# Ligand-receptor analysis reveals putative nerve-derived signals supporting axolotl limb regeneration

**DOI:** 10.64898/2026.12.01.770272

**Authors:** Melissa N. Miller, Nicole L. Calder, Jackson R. Griffiths, Wenxuan Xu, Lily A. Wong, Rebecca E. Batorsky, S. Randal Voss, James R. Monaghan

## Abstract

Limb regeneration in the axolotl salamander requires an intact nerve supply. Prior work has identified a number of nerve-derived signals necessary for limb regeneration, primarily for their ability to promote blastemal cell mitosis. Here, we use cell-cell communication analysis to identify ligands that are supplied by the nerve during limb regeneration and uncover pleiotrophin (PTN), a small peptide implicated in mitogenesis and nerve development. Genetic ablation of *Ptn* leads to a marked loss of recovery after denervation that does not appear to be associated with neurite growth. Other testing suggests that PTN has a minor but consistent effect on the rescue of cell mitosis following denervation. Overall, our findings expand our understanding of the molecular and cellular conditions necessary for successful limb regeneration.

## Introduction

Among vertebrates, salamanders are uniquely capable of complex tissue regeneration throughout their life. Of these, the Mexican axolotl *Ambystoma mexicanum* is unmatched for its ability to regenerate structures such as the brain (Maden et al., 2013; Amamoto et al., 2016; Lust et al., 2022; Wei et al., 2022), heart (Cano-Martínez et al., 2010; Godwin et al., 2017; Pedersen et al., 2021; Dittrich et al., 2026), and spinal cord (O’Hara et al., 1992; Echeverri and Tanaka, 2002; Monaghan et al., 2007; Tazaki et al., 2017). Perhaps the most striking example of axolotl regeneration is that of the limb. Whereas humans are only able to regenerate the distal-most portion of their digit tip in adulthood, axolotls can regenerate the entirety of their limb in a faithful recapitulation of the original structure regardless of amputation level. Limb regeneration is characterized by the formation of the blastema, a highly proliferative cellular mass primarily comprised of lineage-restricted connective tissue progenitors (McCusker et al., 2015; Gerber et al., 2018). These blastema cells are derived from uninjured tissue local to the site of injury that are guided to migrate and accumulate under a specialized wound epithelium called the apical epithelial cap (AEC), whereupon they de-differentiate and proliferate (Wallace, 1981).

As with other examples of complex tissue regeneration observed across the animal kingdom, axolotl limb regeneration is dependent on the presence of an intact nerve supply (Kumar and Brockes, 2012; Farkas and Monaghan, 2017; Stocum, 2011). Following amputation, the injured ends of the peripheral nerves will regenerate and reinnervate the regenerating limb tissue. Denervation of the amputated limb at the time of injury via transection of the nerves at the brachial plexus will not prevent wound healing or AEC development, nor the initial formation of blastema cells. However, reinnervation of the regenerating limb is essential for the cellular proliferation that drives blastema outgrowth. Denervated limbs display a significant reduction in mitosis (Tassava et al., 1974; Maden, 1978). If the limb is denervated after blastema formation, the limb will differentiate with proper morphology, but the resulting overall structure will be disproportionately small (Singer and Craven, 1948; Wells et al., 2021). Taken together, these findings point to a role for the nerve in both initiating and sustaining regenerative mitosis via signaling to the blastema.

It is thought that the peripheral nerves innervating the regenerating tissue provide necessary signals in maintaining a cellular environment that promotes mitosis of blastema cells (Singer, 1952; Singer, 1974; Singer, 1978; Stocum, 2011; Satoh et al., 2012). Sensory nerves emanating from the dorsal root ganglia (DRG), not motor or sympathetic, are in sufficient volume to support regeneration (Singer, 1952; Singer, 1978). Supplementation of DRGs in denervated limbs are sufficient to rescue regeneration in denervated limbs, highlighting that DRGs alone must contain a sufficient quantity of neuronally-derived factors (Kamrin and Singer, 1959; Tomlinson and Tassava, 1987). The receptors for neuronally-derived factors must be present in the blastema. Other criteria for candidate nerve-derived factors have been established over decades of research. Namely, loss of the factor should mimic denervation, while exogenous supplementation of the factor to a denervated limb should rescue blastema cell mitosis to support regeneration (Brockes, 1984; Stocum, 2011). Several molecules have previously been described as nerve-derived signals that support salamander limb regeneration, including substance P (Globus et al., 1991), newt anterior gradient (nAG) (Kumar et al., 2007), FGFs and BMPs (Satoh et al., 2016), and neuregulin 1 (NRG1) (Brockes and Kintner, 1986; Farkas et al., 2016). Given the number of identified nerve-derived signals, and the synergistic effect some appear to impart (Satoh et al., 2016), it is likely that mitotic support regeneration by the nerve depends on multiple factors.

Currently, no unbiased, high-throughput method has been described to discover these nerve-derived ligands. Here, we use single-cell transcriptomic data and perform cell interaction analyses to introduce an unbiased process for uncovering nerve-supplied ligands that promote limb regeneration in the axolotl salamander. Among previously described candidates, we identify pleiotrophin (PTN) as a putative signal from peripheral nerves meeting the established criteria for nerve-derived factors. Our testing of PTN’s function *in vivo* reveals that it is overall dispensable for limb regeneration. However, PTN has a consistent, albeit modest, stimulatory effect on mitosis in blastemal cells following denervation, implying that it may be one of many factors necessary for blastema cell cycling. All together, we provide an approach for identifying and testing cell-specific signaling pathways that support complex tissue regeneration.

## Results

### An axolotl ligand-receptor database permits the uncovering of pro-regenerative signaling pathways

We set out to design an axolotl-specific database for identifying and testing cell-specific signaling pathways that support complex tissue regeneration. The axolotl genome is roughly 32 Gbp, ten-fold larger than the human genome (Keinath et al., 2015; Evans et al., 2018; Nowoshilow et al., 2018; Smith et al., 2019; Schloissnig et al., 2021). Although large, the axolotl genome displays high synteny with the human genome and has been shown to possess relatively few genes thought to be unique to axolotls (Voss et al., 2001; Habermann et al., 2004; Smith and Voss, 2006; Smith et al., 2009; Voss et al., 2011). CellChat is an R package used for performing ligand-receptor signaling analyses on single-cell RNA sequencing data (Jin et al., 2021; Jin et al., 2025). This package includes signaling databases for human, mouse, and zebrafish, with the capability of supplying custom signaling information for other organisms. To analyze signaling interactions in the regenerating forelimb, we first aimed to develop an axolotl version of a CellChat-compatible ligand-receptor signaling database.

In order to maintain translatability to human genetic targets, we used the human ligand-receptor database provided by CellChat to generate database inputs with axolotl gene annotations (Fig. 1A). In brief, we first retrieved all transcript annotations from the v6 axolotl genome (Schloissnig et al., 2021). Owing to both the size of, and redundant annotation within this assembly, we filtered the annotations only for transcripts present in the RNA counts matrices of the input datasets detailed below (Li et al., 2021; Bhuiyan et al., 2024), then matched the human gene symbols contained in the CellChat-provided database to these annotations. We removed cofactors and signaling complexes for which 50% or more of their individual components were unmapped after testing for the annotation of synonymous gene symbols, and removed interactions for which either the ligand or receptor were unannotated. After this mapping, our axolotl database contains 224 pathways comprised of 2,448 unique interactions, representing 77.2% and 75.7% retention from the human database, respectively, with a similar signaling-type composition compared to the original (Figs. 1B,C, S1A). We found that the majority of lost interactions were cases of simple ligands or receptors, i.e., those that do not signal in complexes, for which either the ligand or receptor, or both, did not have a corresponding annotation in the axolotl genome. In the case of complex ligands and receptors, interactions were primarily lost due to those complexes lacking annotations for any of their components.

**Fig. 1.**
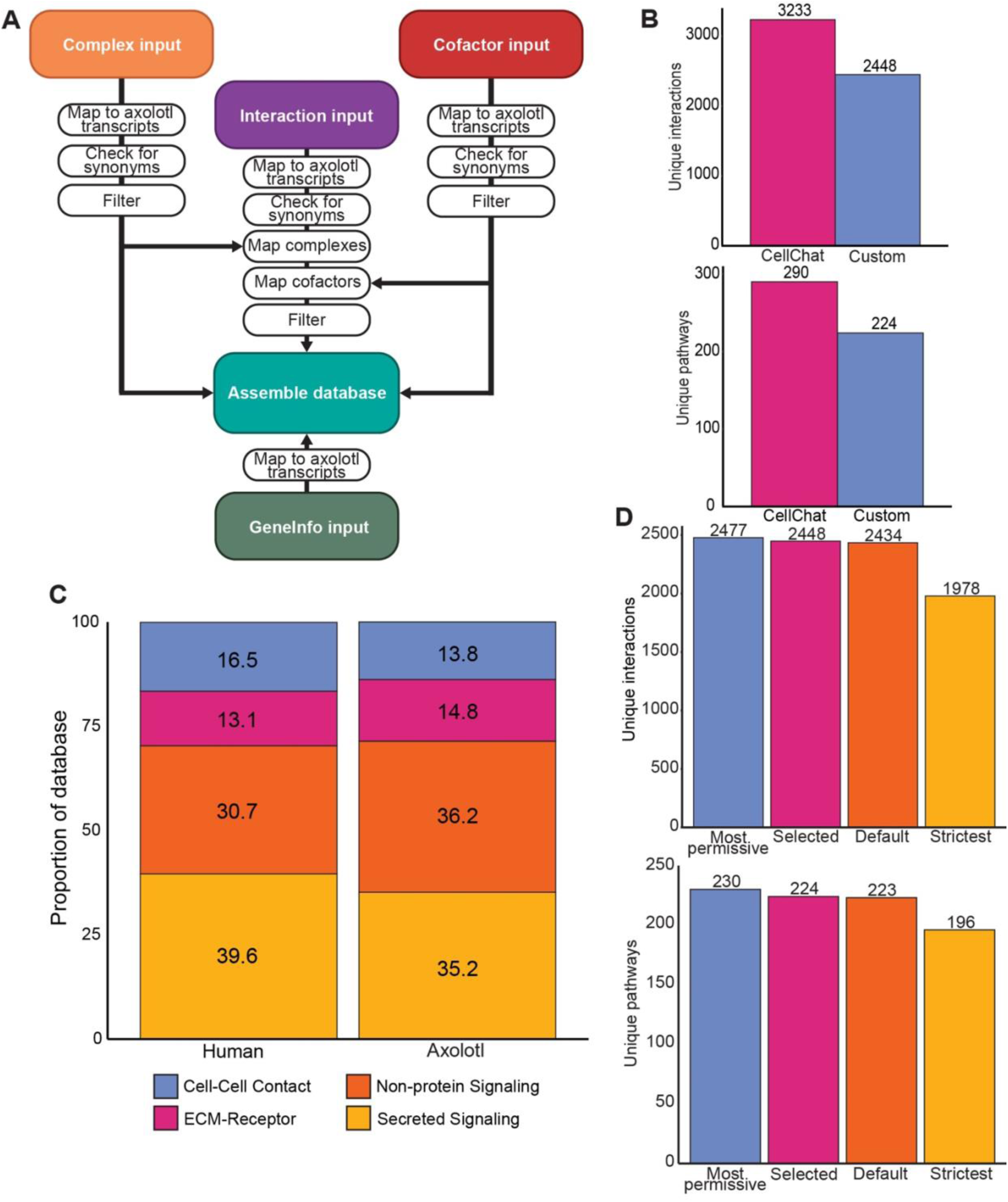
An axolotl ligand-receptor database was generated to analyze signaling patterns in regenerating tissue. A) Schematic of how the ligand-receptor database was built. Each component of the CellChat human database (Jin et al., 2021; Jin et al., 2025) was translated to axolotl transcript annotations contained in the *Ambystoma mexicanum* v6 genome (Schloissnig et al., 2021). B) The number of unique interactions (top) and pathways (bottom) represented in the original human CellChat database and the axolotl database after mapping. C) The signaling-type composition of the original database and the axolotl database. D) The number of unique interactions (top) and unique pathways (bottom) represented in different preparations of the axolotl ligand-receptor database using varying filtering parameters (see Methods). “Selected” indicates the parameters used for the database preparation in this paper.

In compiling our database, we recognized that our approach could be made more or less conservative with different parameters, e.g., checking for synonymous gene symbols, altering the 50% annotation requirement for complexes and cofactors, or excluding annotations derived from the non-redundant (nr) database entirely. Acknowledging this, we wanted to validate that the database we used for downstream analyses would perform similarly to other possible preparations, including the most conservative. We found relatively minimal difference overall between preparations, although as expected the most conservative preparation displays the lowest number and retention of pathways, interactions, and their individual component genes as compared to more permissive preparations (Figs. 1D, S1B). Moreover, the signaling-type composition of each of these databases is largely unaffected (Fig. S1C). Furthermore, given that we limited transcript annotations to those contained in the RNA counts matrices of the particular datasets used for our analyses, we built the database using an unrelated dataset and find that the output is unchanged (Fig. S1D,E) (Hu et al., 2022). Given the high retention of interactions between the human CellChat database and ours, and the similarity between the database preparations tested here, we conclude that our custom axolotl ligand-receptor database captures the majority of signaling interactions present in the regenerating limb and is valid for downstream use.

### Ligand-receptor analysis identifies signaling candidates for nerve-dependent limb regeneration

Considering DRGs are sufficient to support limb regeneration on their own, we next utilized this database to explore the signaling interactions between the peripheral DRG nerve and the regenerating forelimb blastema. To do this, we integrated two previously published single-cell RNA-sequencing datasets derived from axolotl tissue. The first is a limb regeneration timeseries capturing timepoints from 0 hours post amputation (hpa) through 33 days post amputation (dpa) (Li et al., 2021). As we intended to identify nerve-derived signals that promote mitosis in the blastema, we initially examined the 7 dpa mid-bud and 14 dpa late-bud samples, stages at which we would expect that signals from the nerve serve to promote cell proliferation (Satoh et al., 2012; McCusker et al., 2015), and turned our focus to the 14 dpa timepoint. The second dataset derives from homeostatic C3, C4, and C5 cervical dorsal root ganglia (DRGs), which contain the cell bodies of the sensory nerves that project into the forelimb along with other non-neuronal populations including satellite glia and Schwann cells (Bhuiyan et al., 2024). Homogenates of uninjured tissue from the central and peripheral nervous systems promote blastema cell RNA and protein synthesis (Singer, 1974; Globus and Vethamany-Globus, 1977; Singer et al., 1976; Singer, 1978; Tomlinson et al., 1981). Therefore, we reason that nerve-supplied ligands highly expressed in DRGs supplying an uninjured limb support homeostatic tissue maintenance, but that these ligands’ roles may change upon amputation and serve different functions in different cell populations.

In broad agreement with Li et al., 2021 and Bhuiyan et al., 2024, we find that the expected cell types are represented in our integrated data (Li et al., 2021; Bhuiyan et al., 2024). However, we combined the various neuronal DRG populations described in Bhuiyan et al., 2024 into a single “Neuronal” cluster to simplify downstream analyses while maintaining statistical power (Fig. 2A, Table S1). We then used CellChat with our custom database to predict the ligand-receptor interactions between the DRG and limb. In the late-bud blastema, our analysis predicts that neuronal signaling represents the third strongest outgoing signaling strength behind connective tissue and epithelium (Fig. 2B), and primarily signals to these populations as well as to itself (Fig. 2C).

**Fig. 2.**
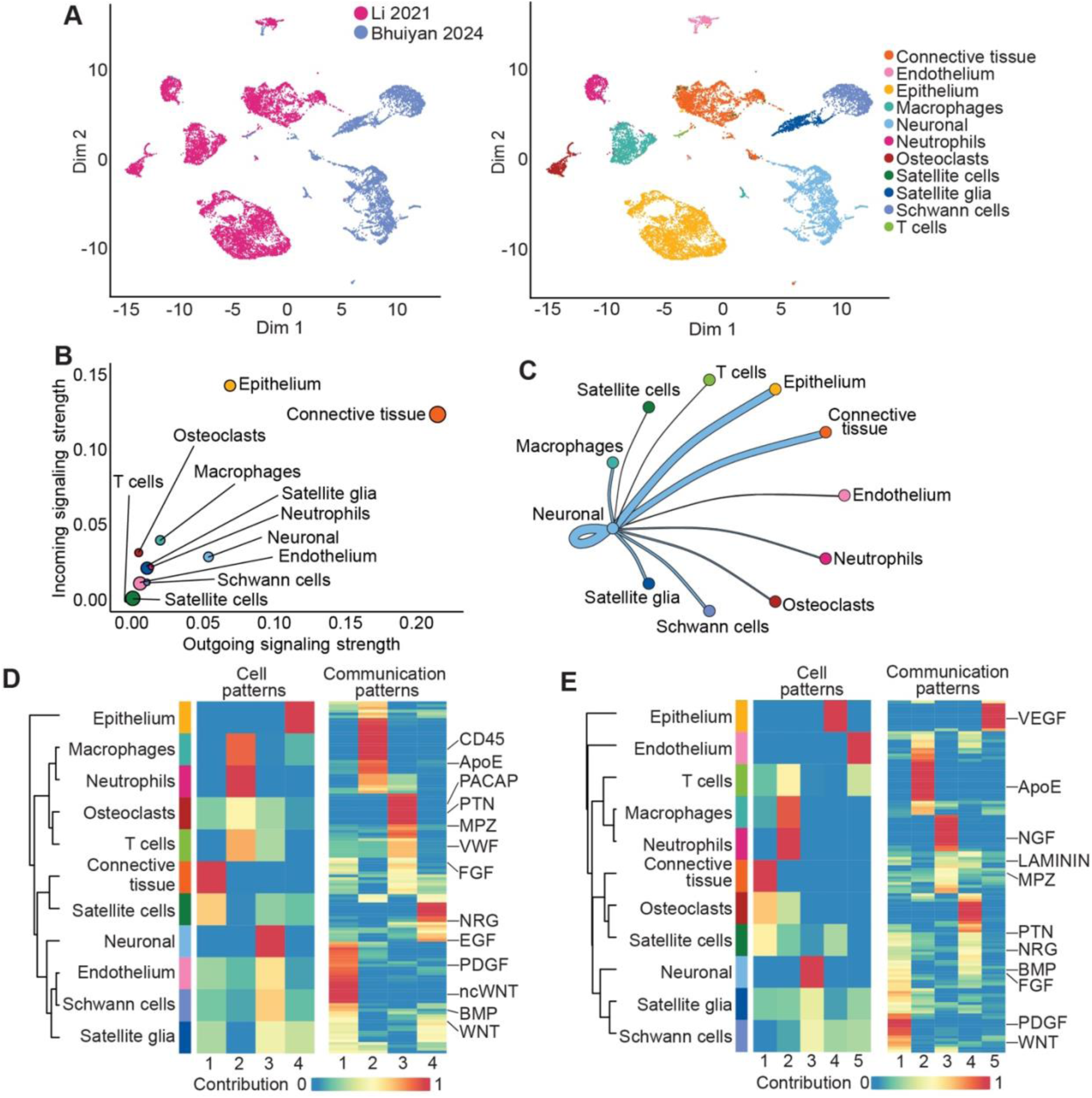
Identification of candidate pathways for pro-regenerative nerve-derived signaling. A) UMAP of merged single-cell sequencing datasets (Li et al., 2021; Bhuiyan et al., 2024) colored by data source (left) and annotated cell type (right). Marker genes used for annotation can be found in (Table S1). B) Scatter plot of predicted outgoing vs. incoming signaling strength for all cell populations in the 14 dpa blastema and homeostatic DRG. C) Predicted signaling strengths outgoing from neuronal DRG cells to other populations. Line width indicates relative strength. D) NMF-based clustering of cell populations and signaling pathways by predicted outgoing signaling strengths. E) NMF-based clustering of cell populations and signaling pathways by predicted incoming signaling strengths.

We performed non-negative matrix factorization (NMF) to group pathways based on their broad signaling patterns, with the goal of uncovering pathways whose signaling flows from neuronal cells to blastemal populations, particularly the epithelium and mesenchymal connective tissue. One pattern best represents the neuronal population’s outgoing signaling, which is in turn represented by pathways characterized by ligands involved primarily in cellular adhesion, neuronal function, and developmental growth (Fig. 2D, Table S2). This outgoing signaling pattern includes the FGF pathway, of which FGF2, FGF7, and FGF8 have been associated with neuronally-derived signaling (Mullen et al., 1996; Satoh et al., 2008; Makanae et al., 2013; Makanae et al., 2014). Several previously described pathways also comprise two NMF patterns best representing signaling incoming to the epithelium and the blastemal mesenchyme, including NRG (Farkas et al., 2016), BMP (Makanae et al., 2013; Makanae et al., 2014), and FGF (Mullen et al., 1996; Satoh et al., 2008; Makanae et al., 2013; Makanae et al., 2014). The receptors of these pathways are widely expressed in the blastema and are involved in a diverse range of processes in vascular and immune cell function, wound healing, and neuronal function (Fig. 2E, Table S2). We also uncovered a few signaling interactions from the blastema to neuronal populations, including the NT and NGF pathways, which may serve as stabilizing or protective signals supporting axon growth (data not shown). Our preliminary analyses therefore identified a host of previously verified and novel signaling pathways derived from the nerve that are supplied to the late-bud regeneration epithelium and blastemal mesenchyme.

### Pleiotrophin is a predicted nerve-derived factor from the DRG

Of the signaling pathways with ligands we predicted to derive from the nerve, we chose to rule out those that were strongly associated with autocrine or intracrine neuronal signaling. Previous work has demonstrated that the neuronal signals supporting limb regeneration are not neurotransmitters (Drachman and Singer, 1971). Given that the database includes several modalities of cell-cell signaling, we therefore chose to exclude ligands that were not secreted proteins, e.g., neurotransmitters or ligands involved in cell-cell adhesivity. We also chose to eliminate pathways with ligands that primarily signal in complex with other proteins. Four pathways met these initial criteria: PTN, PACAP, SLIT, and FGF. Finally, we sought a pathway with a predicted signaling profile that resembles the signaling pattern demonstrated by the neuronal cell population (Fig. 2C). We therefore proceeded with pleiotrophin (PTN) as a pathway best meeting our requirements for a candidate nerve-derived signaling pathway. The PTN ligand is a 15-18 kDa mitogenic cytokine with a wide range of functions, including neural development and tissue repair (reviewed in Deuel et al., 2002; Kadomatsu and Muramatsu, 2004; Jin et al., 2009). Its sequence is 50% identical to midkine (MDK), which has previously been shown to play a necessary role in limb regeneration (Tsai et al., 2020). PTN and MDK are the only two members of a heparin-binding neurite growth factor family and are unrelated to FGF1 and FGF2 (Milner et al., 1989; Rauvala, 1989; Li et al., 1990; Muramatsu, 2002). PTN is of low molecular weight and highly basic (Zhang et al., 1999), properties speculated by *in vitro* co-culture experiments would befit a “neurotrophic factor” (Singer, 1978; Vethamany-Globus et al., 1978).

In a 14 dpa blastema, the epithelium and connective tissue are predicted to be the primary receivers of PTN signal (Fig. 3A). Minor signaling interactions appear between the nerve and immune cell populations, notably macrophages, which aligns with PTN’s known role in macrophage activation following injury (Ochiai et al., 2004; Shen et al., 2017). The single-cell transcriptomic data indicate high homeostatic *Ptn* expression within the neuronal DRG population and more moderate expression by other DRG populations (Fig. 3B). We also performed bulk RNA sequencing of the C3, C4, and C5 DRGs supplying homeostatic and 9 dpa regenerating limbs. We found that *Ptn* is the second most highly expressed secreted ligand in both conditions, with no significant difference in expression (Figs. S2A,B, Table S3). Using fluorescent *in situ* hybridization, we saw that there is no meaningful expression of *Ptn* in an innervated blastema, but considerable colocalization of *Ptn* with neuronal marker *Tubb3* in DRGs supplying both homeostatic and regenerating limbs (Figs. 3C, S2C). Given that previous work has demonstrated the ability of homeostatic brain homogenate to substitute for a nerve supply in a denervated limb (Singer et al., 1976), we also confirmed the coexpression of *Ptn* with *Tubb3* in the central nervous system (Fig. S2D).

**Fig. 3.**
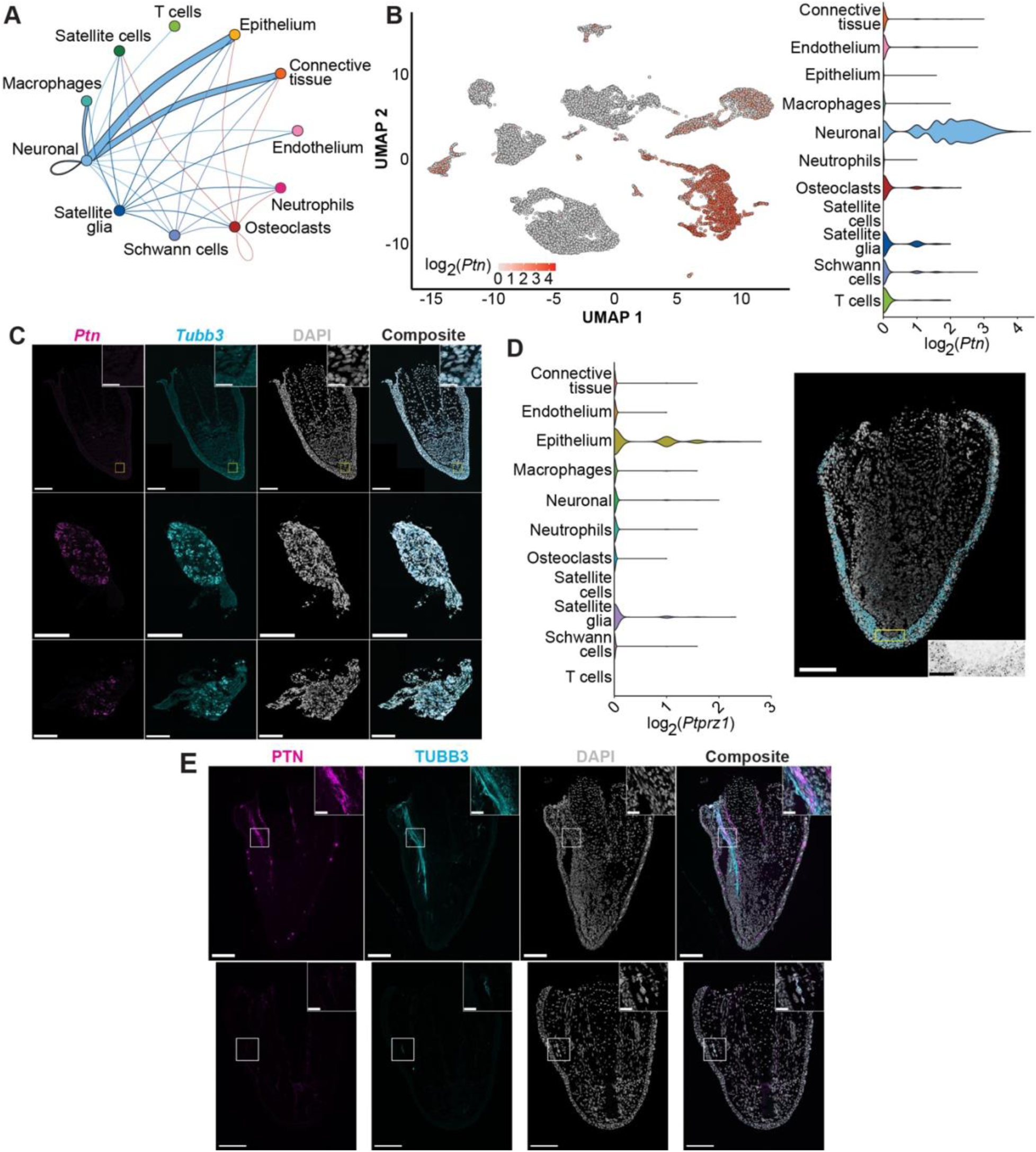
Expression of *Ptn* and its receptors in homeostatic and regenerating tissue. A) Predicted signaling structure of the PTN pathway. Line width indicates relative predicted signaling strength. B) UMAP (left) and violin plot (right) showing the upregulated expression of *Ptn* in DRG populations, particularly neuronal cells. C) *Ptn* (magenta) and *Tubb3* (cyan) expression visualized with HCR-FISH in a 14 dpa blastema (top), homeostatic DRG (middle) and DRG supplying a 14 dpa blastema (bottom). D) Left: violin plot showing the upregulated expression of *Ptprz1* in the epithelium. Right: *Ptprz1* FISH signal from a 14 dpa blastema represented as pseudo-dots overlaid on the DAPI channel, showing strong expression in the epithelium. Inset depicts raw *Ptprz1* signal. E) IHC for PTN (magenta) and TUBB3 (cyan) in 14 dpa innervated (top) and denervated (bottom) blastemas. All scale bars 250 μm and inset scales 50 μm.

We next verified that the receptors for PTN indicated by our CellChat analysis are expressed by the limb blastema populations as predicted. *Ncl* shows ubiquitous expression in the DRG and regenerating limb (Fig. S3A). *Sdc1*, *Sdc2*, *Sdc3*, *Sdc4*, and *Itgb3* show expression throughout the blastema, while *Itgav* demonstrates somewhat lower expression (Fig. S3B). *Ptprz1* displays expression within the regeneration epithelium, as predicted (Fig. 3D). PTN-PTPRZ1 signaling is known to regulate cell-cell adhesion, cell migration, and the epithelial-mesenchymal transition (EMT), in part via alteration of the phosphorylation of beta-catenin and thereby modulation of the canonical WNT signaling pathway (Xia et al., 2019). Given the importance of neuronal signaling in supporting AEC integrity (Trampusch, 1964; Salley and Tassava, 1981; Satoh et al., 2008), the expression of *Ptprz1* in the epithelium suggests a role for PTN-PTPRZ1 signaling in the maintenance of the AEC by the nerve (Stocum, 2011; Stocum, 2019).

If PTN peptide is translated in the DRG as anticipated, we expect that the PTN supply to the limb will be lost upon denervation (Singer, 1978). In a normally innervated regenerating limb, PTN peptide is seen in the nerve fibers within the blastema (Fig. 3E). When the forelimb nerves are transected at the brachial plexus, the presence of PTN in these nerve fibers is lost (Fig. 3E), confirming that *Ptn* is transcribed and translated by neuronal cells in the DRG, and that the PTN peptide is shuttled via nerve fibers to its receptors in the blastema.

### Pleiotrophin may support reinnervation of the regenerating limb

Having demonstrated *Ptn* expression by the neuronal DRG population and the presence of its receptors in the regenerating blastema, we next sought to characterize its function *in vivo*. Due to the association of PTN with the promotion of neurite outgrowth (Rauvala, 1989; Li et al., 1990; Hampton et al., 1992; Raulo et al., 1994; Kinnunen et al., 1996; Bao et al., 2005; Raulo et al., 2005; Fukazawa et al., 2008; Yanagisawa et al., 2010; Tang et al., 2019), maintenance of progenitor plasticity (Himburg et al., 2012), cellular migration (Maeda and Noda, 1998; Mikelis et al., 2009; Lamprou et al., 2020), and mitogenesis (Li et al., 1990; Silos-Santiago et al., 1996; Vacherot et al., 1999; Papadimitriou et al., 2000), we expect that neuronal supply of PTN to the blastema supports these same processes within the context of limb regeneration.

We first wanted to test if PTN is necessary for recovery from denervation. In salamanders, denervation after wound healing but prior to blastema formation leads to histolytic regression of the limb, which can in turn reestablish contact with regenerating nerve axons and thereby recover the regenerative process (Butler and Schotté, 1941; Schotté and Butler, 1941; Thornton, 1953; Petrosky et al., 1980). Using two highly edited F_0_ crispant adults, we generated a clutch of F_1_ compound mutants in which *Ptn* is functionally ablated in the second and third exons (Fig. S3A). The left and right forelimbs of these animals were amputated, followed by denervation of the right limb at 5 dpa. Both the innervated and denervated limbs of control animals regenerated normally. The F_1_ animals displayed significantly reduced success of regeneration following denervation and the regression of limb tissue, although all innervated contralateral limbs were able to regenerate (Fig. 4A).

**Fig. 4.**
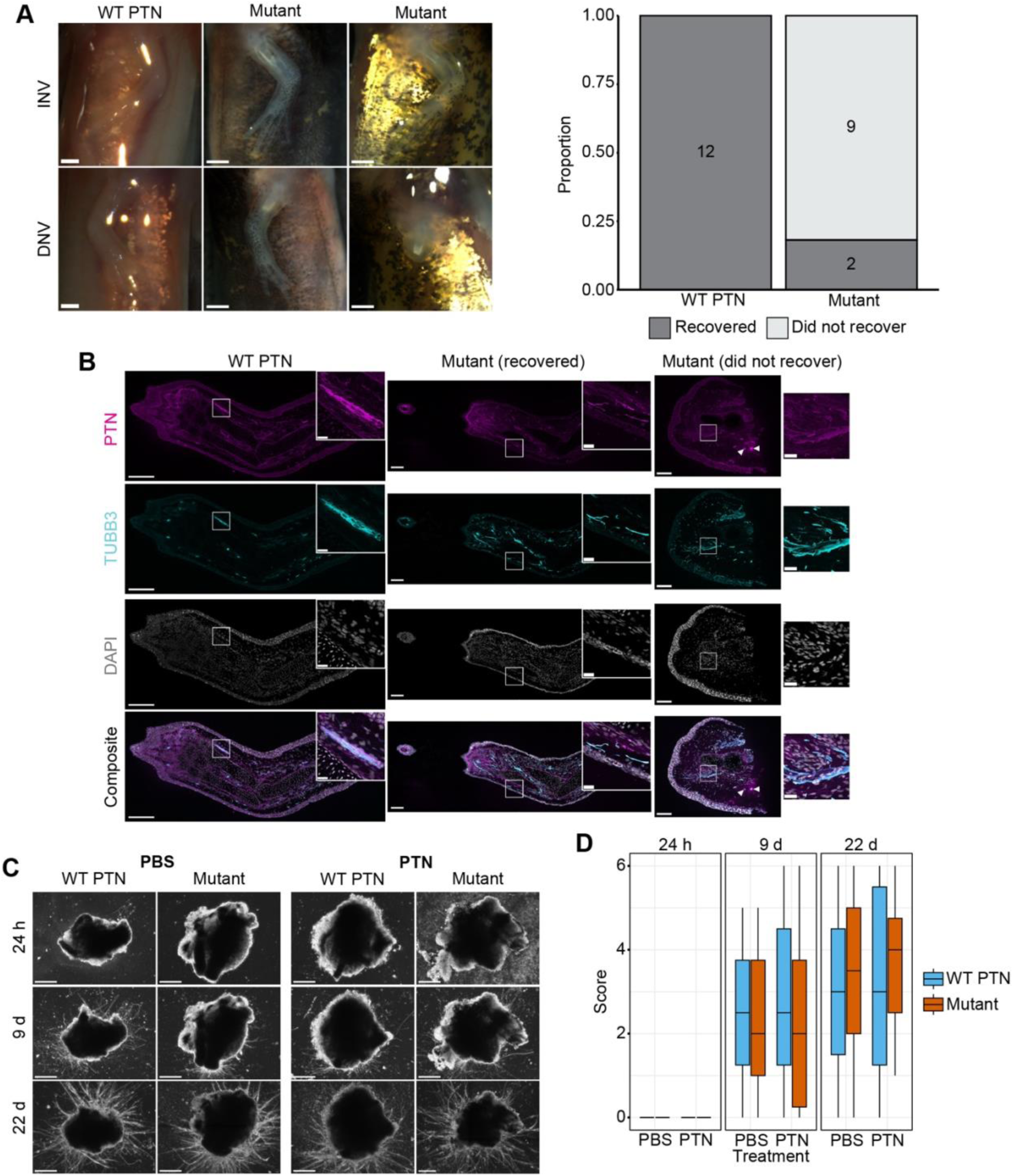
Lack of recovery from denervation in PTN mutants, but limited impact on neurite growth. A) Left: representative innervated and denervated limbs at 70 dpa in WT PTN animals, PTN mutants who recovered from denervation, and PTN mutants who failed to recover from denervation. Right: quantification of the number of animals recovering from denervation by 70 dpa in WT PTN animals and PTN mutants. B) IHC for PTN and TUBB3 in 70 dpa denervated limbs from WT PTN animals and PTN mutants who did or did not recover from denervation, showing rich innervation in all conditions. Arrowheads indicate autofluorescence. C) Representative images of DRGs from WT PTN animals and PTN mutants at 24 hours, 9 days, and 22 days post plating. D) Boxplots showing the distribution of assigned neurite outgrowth score for DRGs from WT PTN animals and PTN mutants at 24 hours, 9 days, and 22 days post plating. Boxplot whiskers were generated with the Tukey method. Scale bars in A: 1 mm. All other scale bars 250 μm and inset scales 50 μm.

All innervated limbs, denervated control limbs, and the denervated limbs of F_1_ mutants that recovered from denervation display rich innervation at 70 dpa (Fig. 4B). The denervated limbs of F_1_ mutants that failed to regenerate after denervation also show some innervation, suggesting that the loss of PTN does not entirely prevent limb re-innervation. Denervated limbs are typically able to resume blastemal proliferation and tissue outgrowth once the transected nerve fibers themselves regenerate and re-innervate the limb (Butler and Schotté, 1941; Schotté and Butler, 1941; Thornton, 1953; Petrosky et al., 1980). Given PTN’s known role in promoting neurite outgrowth (Rauvala, 1989; Li et al., 1990; Hampton et al., 1992; Raulo et al., 1994; Kinnunen et al., 1996; Bao et al., 2005; Raulo et al., 2005; Fukazawa et al., 2008; Yanagisawa et al., 2010; Tang et al., 2019), we speculate that the lack of recovery from denervation seen in the F_1_ mutants could be due to inhibited neurite healing in the transected nerve and thus a delay in limb re-innervation. We reason that this delay prevents re-innervation within an adequate window of time, leading to the functional inability of the AEC to sustain the regenerative process.

To determine whether PTN plays a role in neurite outgrowth, we turned to a DRG culturing model (Athippozhy et al., 2014). We collected DRGs from control animals and an F_2_ generation of *Ptn* mutants and semi-embedded them in Geltrex for 24 hours before treatment with media containing PBS or 100 ng-mL^-1^ purified PTN peptide, which is 86% identical to axolotl PTN. Culture media was refreshed every three days until 13 days post plating. Phase-contrast z-stacks of each DRG was captured at 24 hours post embedding (pre-treatment), then at 9 and 22 days post embedding. DRGs were assigned a score from 0-6 based on observed neurite density, width, and length. All pre-treatment DRGs were assigned a score of 0, indicating no or very few observable neurites (Fig. 4C,C’). By 9 days, we saw a significant increase in neurite growth across all conditions. This growth was not appreciably different between wildtype and mutant *Ptn* DRGs with no PTN supplementation, nor between DRGs supplemented with a PBS control and PTN peptide (Figs. 4C,D). While we anticipated that there could be a loss of neurite density by 22 days post embedding in untreated *Ptn* mutants, we did not observe a meaningful decrease in neurite volume in any condition between 9 and 22 days post embedding (Fig. 4C,D).

All together, our culture model was unable to show a role for soluble PTN in promoting neurite outgrowth in DRGs *in vitro*, suggesting that PTN may not play a critical role in promoting reinnervation of the regenerating limb. This contrasts with its observed roles both *in vitro* and *in vivo*, where PTN acts as a neuroprotective agent and promotes neurite extension and branching, which are associated with functional recovery (Takeda et al., 1995; Bao et al., 2005; Höke et al., 2006; Mi et al., 2007). Reinnervation would potentiate the supply of nerve-derived ligands, PTN among them, to the regenerating limb tissue.

### Pleiotrophin moderately supports mitogenesis in the limb blastema

While the neuritogenic function of PTN in the axolotl DRG is uncertain, we have demonstrated the expression of several of its known receptors in the limb blastema (Figs. 3D, S2B,C). During limb regeneration, neuronal signaling sustains the AEC function and stimulates mesenchymal cell proliferation (Tassava et al., 1974; Maden, 1978; Satoh et al., 2008). Denervated limbs display markedly lower mitogenesis compared to innervated controls (Tassava et al., 1974; Maden, 1978; Goldhamer and Tassava, 1987). Among its many roles, PTN is a known mitogen for some cell populations (Milner et al., 1989; Li et al., 1990; Fang et al., 1992; Souttou et al., 1997; Papadimitriou et al., 2000). As we had identified the PTN pathway at 14 dpa, whereupon the blastema has formed and initiated proliferation, we chose to specifically examine PTN’s mitogenic properties at this stage. If PTN signaling from the nerve supports blastemal cell proliferation as expected, supplementation of PTN peptide to denervated limbs should suffice to increase the proportion of proliferating blastemal cells.

To this end, we amputated the left and right forelimbs of F_2_ *Ptn* mutants. We denervated the right limb at 10 dpa, by which time both limbs had healed and begun to amass blastemal tissue. Beads soaked in PTN peptide or PBS were inserted into the right limb at the time of denervation, an approach that has previously been used to demonstrate the necessity of other nerve-derived ligands in limb regeneration (Satoh et al., 2008; Satoh et al., 2011; Makanae et al., 2013; Makanae et al., 2014; Farkas et al., 2016). Fresh beads were inserted at 14 dpa. At 16 dpa, limbs were pulsed with 5-ethynyl-2’-deoxyuridine (EdU) for 3 hours before collection. There was a significant decrease in the proportion of cells in S phase between innervated and denervated limbs treated with either PTN or a PBS control. PTN supplementation in denervated limbs promoted a modest, but ultimately insignificant, increase in the proportion of cells in S phase compared to denervated limbs containing beads soaked in PBS (Fig. 5A). We also performed this experiment in a FUCCI (Fluorescent Ubiquitination-based Cell Cycle Indicator) line, which are used to visualize cell cycle stage (Duerr et al., 2022). Similarly to the F_2_ animals, we saw no appreciable rescue of mitosis in denervated limbs supplemented with PTN-soaked beads (Figs. S5A,B).

**Fig. 5.**
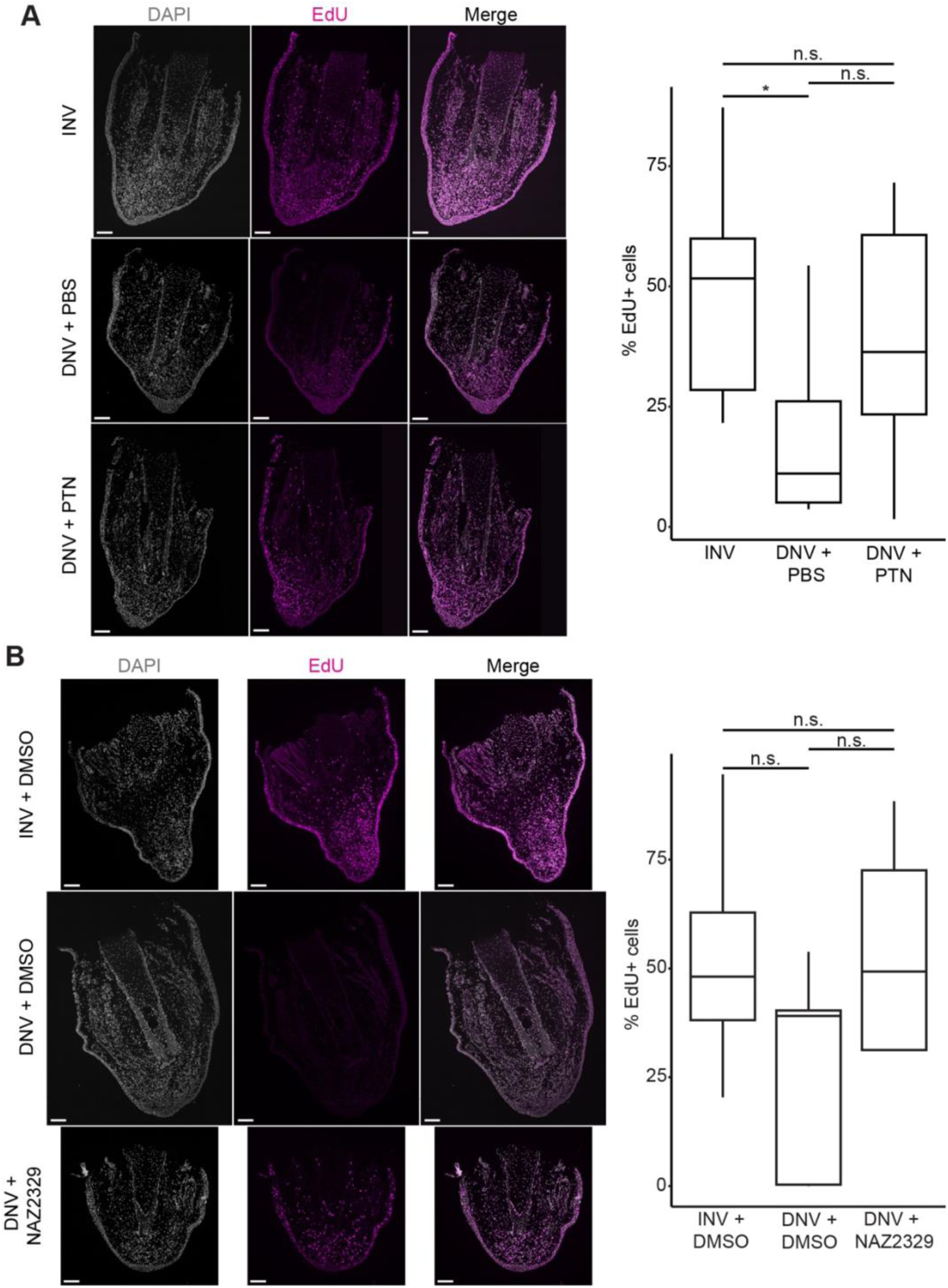
Rescue of cell cycling with exogenous PTN supplementation or PTPRZ1 inhibition. A) Left: EdU+ cells (magenta) in innervated limbs, denervated limbs implanted with PBS-soaked control beads, and denervated limbs supplemented with PTN-soaked beads. Right: quantification of EdU+ cells in each condition. INV *n* = 9; PBS *n* = 4; PTN *n* = 5. B) Left: EdU+ cells in innervated limbs, denervated limbs treated with a DMSO control, and denervated limbs treated with 75 μM NAZ2329. Right: quantification of EdU+ cells in each condition. INV *n* = 4; DMSO *n* = 5, NAZ2329 *n* = 4. All scale bars 250 μm. Boxplot whiskers were generated with the Tukey method. Statistical testing was performed with one-way Wilcox rank-sum tests (*; *p* < 0.05. n.s.; not significant).

PTN signals through many receptors (reviewed in Wang, 2020; Papadimitriou et al., 2022), as our ligand-receptor analysis also indicated. Of these, the interaction of PTN with its receptor PTPRZ1 is particularly well characterized. *Ptprz1* is expressed in proliferative regions of the developing brain (Levy et al., 1993), and is involved in PTN-mediated proliferation of hematopoietic stem cells (Himburg et al., 2010; Himburg et al., 2012). Single-cell data revealed specific expression of *Ptprz1* in the regeneration epithelium at 14 dpa, which we also observed *in situ* (Fig. 3D). PTN binding induces PTPRZ1 dimerization on the cell surface, inhibiting its constitutively active phosphatase activity (Meng et al., 2000; Pariser et al., 2005; Fukada et al., 2006; Perez-Pinera et al., 2006). Thus, we focused on the PTN-PTPRZ1 signaling interaction as a potentially conserved mitogenic mechanism in the regenerating axolotl limb.

We wondered whether inhibiting PTPRZ1 could mimic PTN’s action and promote proliferation in the blastema mesenchyme. To test this, we amputated and denervated F_2_ *Ptn* mutants as above and treated animals with PTPRZ1 inhibitor NAZ2329 or a DMSO control added to their housing water. Similarly to denervated limbs supplemented with PTN-soaked beads, we see a modest increase in EdU^+^ cells in denervated, NAZ2329-treated limbs compared to the denervated control (Fig. 5B). PTPRZ1 inhibition did not significantly rescue cell cycling in denervated limbs, suggesting that the downstream effect of PTN-PTPRZ1 signaling in the regenerating epithelium is not strongly mitogenic.

Taken together, our results show that PTN moderately promotes cell cycling in the mid-bud blastema, possibly by inhibiting the phosphatase activity of PTPRZ1. Because PTN plays many roles in other systems, our findings suggest that its functions in the blastema may not primarily involve promoting cell cycling. This contrasts with other previously discovered nerve-derived ligands, and conflicts with the classically defined parameters for the long-sought “neurotrophic factor” (Tomlinson et al., 1981; Brockes, 1984; Albert et al., 1987; Kumar et al., 2007; Stocum, 2011; Farkas et al., 2016; Farkas and Monaghan, 2017). We consider the implications of our experimental results in the discussion.

## Discussion

Salamanders like the axolotl are valuable translational models for understanding complex tissue regeneration. Regeneration, including that of whole limbs, is dependent on innervation of the regenerating tissue, a phenomenon which is conserved throughout the animal kingdom (Kumar and Brockes, 2012). This characteristic has led many researchers to seek the molecular basis of nerve-dependent regeneration, implicating various nerve-derived molecules in the process (reviewed in Farkas and Monaghan, 2017). However, studies of nerve-derived proteins supporting tissue regeneration have historically relied on low-throughput approaches that lack the context of neuronal signaling within the regenerative tissue environment. Here, we describe an unbiased approach to discover nerve-derived ligands and explore PTN as a pro-regenerative signaling pathway.

We first used axolotl gene annotations to adapt a human ligand-receptor database to axolotl transcriptomic data. We found that our custom database retained a majority of interactions represented in the original human database from CellChat (Jin et al., 2021; Jin et al., 2025), and that our approach to building this database is reproducible when applied to other single-cell sequencing datasets as well as when the preparation strategy is varied. One caveat to our approach is that many of the direct ligand-receptor interactions that have been described in humans and mice, the evidence for which is compiled in their respective CellChat databases, currently have not or cannot be completely verified in axolotl. Thus, the database prepared using human ligand-receptor interactions may not be perfectly reflective of interactions in the axolotl; however, axolotl and human biology overall display considerable homology in genetic and molecular processes (Nowoshilow et al., 2018; Smith et al., 2019; Schloissnig et al., 2021), so we expect that our predicted interactions can reasonably be considered to function similarly in axolotl.

To identify nerve-derived signals, we applied our database to single-cell transcriptomic data from regenerating limb tissue integrated with data from homeostatic DRGs that are known to innervate the limb (Li et al., 2021; Bhuiyan et al., 2024). We identified several signaling pathways supplied by the nerve to the regenerating limb, some of which had been previously explored as neurotrophic ligands promoting tissue regeneration. Of the pathways represented in our ligand-receptor analyses, the PTN pathway best met the expected behavior of a nerve-derived signal promoting limb regeneration. We have shown that PTN signaling from the nerve is predicted to target both epithelial and mesenchymal blastema populations. *In situ* visualization of transcripts of *Ptn* and its receptors in the DRG and limb corroborates the transcriptional dynamics of these genes as predicted by CellChat. The PTN peptide is also supplied to the regenerating limb via sensory nerve fibers and is lost upon denervation. PTN has been implicated in various pro-regenerative functions, including promoting neurite outgrowth (Rauvala, 1989; Li et al., 1990; Hampton et al., 1992; Raulo et al., 1994; Kinnunen et al., 1996; Bao et al., 2005; Raulo et al., 2005; Fukazawa et al., 2008; Yanagisawa et al., 2010; Tang et al., 2019), protecting against cell death after injury (reviewed in Lei et al., 2025), and stimulating mitogenesis (Milner et al., 1989; Li et al., 1990; Fang et al., 1992; Souttou et al., 1997; Papadimitriou et al., 2000; Bernard-Pierrot et al., 2001).

Our *in vivo* testing of PTN function confirmed our prediction that sensory nerves supply the peptide to the blastema. However, we find that the role of PTN in promoting mitogenesis in the limb is relatively minor. Although PTN has been shown to stimulate mitogenesis in several systems, it fails to induce proliferation in cultured human dermal fibroblasts (Pufe et al., 2003), and inhibits proliferation in neural stem cells (Hienola et al., 2004). There are several possible explanations for this discrepancy. Both a short 15 kDa form and a long 18 kDa form of PTN have been found to exist, of which only the smaller form is mitogenic (Souttou et al., 1997), but the longer form of PTN is commercially available (Lu et al., 2005). This commercial peptide is also typically generated in prokaryotic systems (Laaroubi et al., 1995; Souttou et al., 1997), and differences in the particulars of protein folding in prokaryotes could impact the function of PTN in eukaryotic systems (Bernard-Pierrot et al., 1999). The limited effect shown by PTN when supplemented to denervated limbs could be explained by the nature of its production. Additionally, PTN activity appears to differ when it is in a soluble form versus bound to a substrate, typically heparin. Several groups have shown that the addition of heparin to culture media potentiates the proliferative action of PTN (Szabat and Rauvala, 1996; Vacherot et al., 1999). It is thought that much like FGF2, PTN dimerizes in the presence of heparin, and that this dimer is its mitogenically active form (Bernard-Pierrot et al., 1999). In our supplementation experiments, it is possible that the endogenous levels of heparin in the blastemal environment were simply insufficient to meaningfully convert the exogenously added PTN into a mitogenic dimer. Very high levels of soluble PTN without additional heparin have been shown to inhibit proliferation *in vitro* (Szabat and Rauvala, 1996).

PTN signals through many receptors (reviewed in Wang, 2020; Papadimitriou et al., 2022), as our ligand-receptor analysis also indicated. Of these, the interaction of PTN with its receptor PTPRZ1 is particularly well characterized. PTPRZ1 is a constitutively active receptor that can exist in three different forms, all of which PTN binds with high affinity (Maeda et al., 1996). PTPRZ1-A and PTPRZ1-B are longer and contain a transmembrane domain and two phosphatase domains. In contrast, PTPRZ1-S arises from cleavage at the cell surface and is a highly soluble secreted form containing only the extracellular domain and does not demonstrate phosphatase activity (Grumet et al., 1994; Fukazawa et al., 2008). PTN-mediated inactivation of PTPRZ1-A/B prevents the dephosphorylation of β-catenin, thereby leading to its destruction and inhibiting the canonical Wnt pathway (Meng et al., 2000). In early stages of regeneration, both the canonical and non-canonical Wnt pathways are required for blastema formation, dedifferentiation, and distal outgrowth (Stoick-Cooper et al., 2007; ten Berge et al., 2008; Lovely et al., 2022). Although we cannot exclude the possibility of other ligands interacting with PTPRZ1, including MDK and FGF2, PTN has been shown to act with especially high potency, and it has not been established whether other ligands of PTPRZ1 are able to functionally inhibit its phosphatase activity (Maeda et al., 1996; Meng et al., 2000; Pariser et al., 2005; Fukada et al., 2006; Maeda et al., 2010; McClain et al., 2012; Xu et al., 2014). Given the strong expression of *Ptprz1* in the regenerating epithelium, and that the AEC is highly secretory to the blastemal mesenchyme, both of growth factors and extracellular matrix (ECM) molecules (Young et al., 1985; Young et al., 1989; Tassava et al., 1996), it is interesting to consider which form of PTPRZ1, if any in particular, is predominately produced by the AEC, which we cannot discern from the transcriptomic data used in our analyses. PTPRZ1-S secreted into the blastemal mesenchyme could sequester PTN in the ECM and prevent it from inhibiting canonical Wnt signaling. Immobilized PTN in the ECM could also be a mitogenically active form (Papadimitriou et al., 2000). Alternatively, PTPRZ1-A/B expression might instead maintain a necessary balance of canonical and non-canonical Wnt signaling, at later stages permitting the appropriate re-differentiation of regenerating tissues such as cartilage. Indeed, a recent study taking a similar approach to ours used CellChat ligand-receptor analysis to uncover signals from the DRG that support nerve-dependent fracture healing in mice, with PTN as the top candidate (Xu et al., 2026). While beyond the scope of this paper, determining which form of PTPRZ1 is active at each stage of limb regeneration represents an important avenue to a complete understanding of PTN’s function *in vivo*.

In response to nerve injury, *Ptn* is upregulated in motor and sensory neurons, as well as Schwann cells distal to the injury site (Blondet et al., 2005; Höke et al., 2006; Mi et al., 2007). One study, however, found no evidence of an increase in *Ptn* expression in the DRG post axotomy (Costigan et al., 2002). We did not see an increase in *Ptn* expression in DRGs supplying a regenerating limb. Prior microarray sequencing has also shown that although the axolotl DRG displays a strong transcriptional response to injury (Athippozhy et al., 2014), *Ptn* was not differentially expressed between 0 and 5 days post-excision. Because nerve supply to the blastema is critical to regenerative success, we turned to this DRG culture model to determine whether PTN is capable of stimulating neuritogenesis *in vitro*. We found no appreciable loss of neurite volume in DRGs from F_2_ *Ptn* mutants, nor an increase in neurite volume in DRGs from wildtype or mutant *Ptn* animals treated with exogenous PTN. This suggests to us that PTN’s role in neuritogenesis may be minor, or may be compensated for by other factors like FGF2.

Despite a lack of clear PTN-mediated neuritogenesis *in vitro*, it is interesting to consider the role of the regenerative environment in nerve growth and how PTN might function in that context. Extracts from blastema tissue stimulate neurite outgrowth (Boilly, 1999), and axons projecting from DRGs demonstrably orient towards a blastema when co-cultured (Tonge and Leclere, 2000). PTN receptors SDC3 and PTPRZ1 have both been found to function in PTN-mediated neuritogenesis (Raulo et al., 1995; Nolo et al., 1995; Fukazawa et al., 2008), with culture dishes pre-coated with the soluble form of PTPRZ1 particularly supportive of neurite growth (Maeda and Noda, 1996). PTN sequestered in the ECM, possibly by soluble phosphacan secreted by the AEC, could act as a guidance molecule for growing axons; additionally, PTN present in the ECM could be recognized by other neuronal receptors such as SDC3 to induce neurite growth (Raulo et al., 1994; Nolo et al., 1995; Maeda and Noda, 1996; Nishiwaki et al., 1998). Furthermore, although heparin potentiates the mitogenicity of PTN, it appears to have an inhibitory effect on PTN’s neuritogenic capacity (Kinnunen et al., 1996; Vacherot et al., 1999). This could be due to the dimerization of PTN upon binding to heparin and heparin-like molecules, including some glycosaminoglycans (GAGs). As discussed above, the dimerized form is thought to be the mitogenic form, whereas the monomeric form instead regulates neurite growth (Bernard-Pierrot et al., 1999). A spatiotemporal balance of phosphacan, heparin, and other GAG production by the AEC and blastemal mesenchyme could regulate the function of PTN. Thus, although our *in vitro* DRG culture model did not strongly implicate PTN in neurite growth, the regenerative environment may provide the necessary molecular background to enable PTN’s neuritogenic capability.

Because FGF2 has been described as a nerve-derived ligand necessary for limb regeneration (Mullen et al., 1996; Makanae et al., 2013; Makanae et al., 2014; Yamamoto et al., 2021; Nakayama et al., 2026), the relationship between FGF2 and PTN signaling is also of note. FGF2 and PTN appear to behave similarly *in vivo*, albeit in opposing roles. In the axolotl, the ECM undergoes extensive remodeling upon amputation, characterized by high expression of matrix metalloproteinases (MMPs) sustained by neuronal signaling (Mescher and Munaim, 1986; Yang et al., 1999; Satoh et al., 2008). This MMP-mediated ECM remodeling is critical for initiating regeneration, and inhibiting it leads to regenerative failure ending in scarring (Vinarsky et al., 2005; Satoh et al., 2011). This remodeling process is necessary in part to release ECM-bound growth factors, FGF2 among them. Additionally, the increase in GAG synthesis seen at amputation could include heparin (Young et al., 1989), which helps release FGF2 from the ECM in a biologically active form (Bashkin et al., 1989). Like FGF2, PTN is also homeostatically supplied and sequestered in the ECM, which may modulate its activity (Vacherot et al., 1999). When released, PTN suppresses the mitogenic effect of FGFs (Szabat and Rauvala, 1996), but this impact is reversed when heparin is also supplied (Hienola et al., 2004). Interestingly, FGF2 stimulates PTN production in cultured cells (Li et al., 1992), possibly indicating a regulatory mechanism for FGF2-induced mitosis. Regardless, our supply of exogenous PTN to denervated limbs may have countered the proliferative activity of endogenous FGF2, especially without the addition of heparin.

Midkine (MDK), which shares 50% sequence similarity with PTN, is also necessary for establishing a pro-regenerative cellular environment. *Mdk* expression is upregulated in the basal AEC and blastemal progenitors (Tsai et al., 2020), independent of limb innervation (Monaghan et al., 2009). MDK generated in the AEC and blastemal progenitors may compensate for the loss of PTN in denervated limbs. While MDK-soaked beads are unable to stimulate cellular proliferation (Mitsiadis et al., 1995), MDK mutant axolotls do not display significant difference in blastema cell mitosis, but MDK in excess appears to suppress cellular proliferation (Tsai et al., 2020). It is possible that MDK and PTN exhibit some functional redundancy, as they have been shown to execute related functions *in vivo* (Kaneda et al., 1996; Muramatsu, 2002; Muramatsu, 2010). The possibility for their functional redundancy is supported by the fact that PTN is elevated in MDK^-/-^ mice, although MDK is not elevated in PTN^-/-^ mice (Herradon et al., 2005). While we did not explore the possibility for compensatory signaling by MDK in the absence of PTN, nevertheless an important future goal will be to elucidate the complementary functions of these molecules in nerve-dependent limb regeneration.

Here we have demonstrated an approach to uncovering novel signaling interactions between the nerve and populations in the regenerating limb. *In silico* analyses of single-cell transcriptomic datasets lay the groundwork for functionally testing identified targets *in vivo*. Although we focused our analysis on the 14 dpa timepoint from the limb regeneration timecourse, at which point the blastema has already formed, our approach could be applied to other stages to explore the signals from the nerve or other tissues that, e.g., support the transition from the wound-healing response to a pro-regenerative blastemal environment. This approach can also be expanded to other datasets than those explored here, such as those from mammalian tissue, or integrated with epigenetic sequencing technologies to better understand how species-specific signaling interactions might alter cell states to promote regeneration. All told, the work presented here may be replicated for many other targets in pursuit of a comprehensive understanding of complex tissue regeneration that may inform clinical therapies for humans.

## Materials and Methods

### Building the axolotl ligand-receptor database

The human ligand-receptor database was accessed through the CellChat R package (Jin et al., 2021; Jin et al., 2026), and axolotl gene annotations were retrieved from the v6 genome (Schloissnig et al., 2021). Axolotl gene annotations were limited to genes present in the counts matrices of the input datasets (Li et al., 2021; Bhuiyan et al., 2024). For the “complex” and “cofactor” inputs, each component was first checked for synonymous symbols using the human “gene info” input. Individual components were then mapped to axolotl genes with no specific priority given to human annotations over those from the nonredundant database. Complexes or cofactors for which 50% or more of the individual components were not matched with an axolotl gene were removed. For the “interaction” input, simple ligands and receptors were similarly tested for synonymous symbols and then mapped to axolotl genes, while ligands or receptors that signal in complex were matched to the complex input preparation. Interactions for which either the ligand or receptor, or both, were unannotated were removed. Finally, cofactors for each interaction were matched to the cofactor input preparation. The “Symbol” column of the “gene info” input was mapped to axolotl gene annotations, after which the synonymous symbols for unmapped genes were tested for axolotl annotations. Genes for which neither the official symbol nor any synonyms mapped to axolotl genes were dropped. All scripts used for preparing database inputs can be found at https://github.com/Monaghan-Lab/build-axolotl-DB.

### Single-cell RNA-sequencing data analysis

Limb regeneration timecourse data was accessed from the NCBI SRA under accession PRJNA589484 (Li et al., 2021). Axolotl DRG data was accessed from NCBI GEO with accession number GSE255436 (Bhuiyan et al., 2024). Counts matrices were generated for each dataset using 10X Genomics Cellranger version 7.1.0 against a v6 axolotl genome index (Schloissnig et al., 2021). Matrices were imported into Seurat and merged into one object, then filtered for cells with RNA counts between 1,000 and 25,000; greater than 500 features; and blood cell gene content less than 3%. Counts were normalized with SCTransform with regression for ribosomal and mitochondrial gene content before dimensional reduction and clustering. Clusters were annotated for cell type according to known markers (Table S1).

The CellChat object was created with CellChat v2.1.2 (Jin et al., 2021; Jin et al., 2025) using default parameters except for “min.cells” set to 5 for identifying overexpressed genes and “variable.both” set to False for identifying overexpressed interactions. Communication probabilities were computed with “truncatedMean” at a trim value of 0.1 and correcting for cell population size. The number of NMF patterns were selected with visual inspection of the outputs of “selectK” and “identifyCommunicationPatterns” to discern stable optimal separation of cell types and pathways. Pathways were considered contributors to a given NMF pattern if their contribution was greater than 0.25. Restricting each human interaction to its highest-scoring axolotl gene pair did not change the NMF pattern assignments of the candidate pathways. Gene ontology analysis was performed using clusterProfiler (Yu et al., 2012) for ligands or receptors representing the contributors for the indicated NMF patterns, then GO term redundancy was reduced using the “simplify” function with a cutoff of 0.6.

### Animal procedures, drug treatments, and tissue collections

White *d/d* animals and FUCCI animals used in this study were bred at Northeastern University or were obtained from the Ambystoma Genetic Stock Center. PTN crispants were generated at Northeastern University or the University of Kentucky. Axolotls do not display sexually dimorphic regenerative capacity, so animals used in this study were not screened for sex. All surgeries were performed under anesthesia with 0.01% benzocaine. Amputations were performed through the mid-humerus, after which the skin was gently pulled back and the end of the bone trimmed to promote wound closure. Denervation and tissue collections were performed at indicated timepoints. Prior to DRG or brain removal, animals were sacrificed in 0.05% benzocaine followed by spinal cord transection. All procedures were approved by the Northeastern University Institutional Animal Care and Use Committee.

PTN peptide (Gibco, #450-15-20UG) was resuspended in phosphate buffered saline (PBS) to a concentration of 0.5 mg-mL^-1^ and stored at 4°C. Affi-gel agarose beads (Bio-Rad, #1537301) were soaked in resuspended peptide or a PBS control overnight. The animals’ right limbs were denervated at 10 dpa, at which time beads were implanted. New beads were implanted at 14 dpa, then limbs were collected at 16 dpa. For drug treatments, NAZ2329 (MedChemExpress, #HY-103693) was resuspended in dimethyl sulfoxide (DMSO) at a concentration of 7.5 mM. 75 μL was added to 100 mL housing water at 10 dpa for a final concentration of 7.5 μM. The drug was refreshed every other day for 6 days, after which their limbs were collected and the animals were placed in fresh axolotl housing water.

### Bulk RNA-sequencing tissue collection and data analysis

White *d/d* axolotls were either amputated through the mid-humerus of the right limb or left uninjured. C3, C4, and C5 DRGs were collected at 9 dpa from animals’ right sides and immediately frozen in liquid nitrogen. 6 DRGs were pooled per replicate, and 4 replicates were used per condition. Sequencing and DESeq2 analysis was performed as previously described (Duerr et al., 2025).

### HCR-FISH, IHC, and imaging

Probes for each gene were generated using ProbeGenerator (https://github.com/currie-wfu/HCR_web) and can be found in (Table S4). Tissues were either fresh frozen on liquid nitrogen or fixed in 4% paraformaldehyde (PFA) at 4°C overnight. Fixed tissues were then placed in 30% sucrose at 4°C overnight before embedding. Tissues were sectioned at 12 μm. Slides from fresh frozen tissues were fixed in 4% PFA for 15 minutes at room temperature, then washed with 1X phosphate buffered saline (PBS) three times for five minutes at room temperature before storage in 70% ethanol at 4°C until use. Slides from pre-fixed tissues were baked at 65°C for 15 minutes after sectioning, then stored at -20°C until use. All slides were washed three times in 1X PBS for five minutes before beginning the version 3 hybridization chain reaction fluorescence *in situ* hybridization (HCR-FISH) or IHC protocols as described previously (Lovely et al., 2023; Griffiths et al., 2026). IHC samples were incubated with rabbit anti-PTN antibodies (Cell Signaling Technology, #54934) and mouse anti-TUBB3 antibodies (Invitrogen, #480011), then stained with Alexa-fluor 647 conjugated goat anti-rabbit (Invitrogen, #A21244) and Alexa-fluor 594 conjugated goat anti-mouse (Invitrogen, #A11032) secondary antibodies.

All IHC and FISH images were taken on a Zeiss LSM 800 or LSM 880 confocal microscope, respectively, at 20X magnification capturing 5 z-planes per tissue section, then processed in Zen software. FISH images were captured with Airyscan fast settings followed by Airyscan processing with automatic 2D settings. A maximum intensity projection along the Z-axis was applied to all images, followed by tile stitching. Gamma correction was applied to DAPI channel images as needed.

### EdU labeling, imaging, and cell cycle stage analysis

Animals were injected intraperitoneally with 5-Ethynyldeoxyuridine (EdU) at a dose of 8 μg/gram of animal 3 hours prior to tissue collection. Tissues were placed in 4% PFA and processed as described above. Slides were then stained with Alexa-fluor 680 conjugated azide with CLICK chemistry as previously described (Duerr et al., 2020). Slides were imaged on a Zeiss LSM 800 confocal microscope using a 20X objective and 5 z-planes. Images were processed with a maximum intensity projection followed by stitching. Gamma correction was applied to DAPI channel images as needed.

Nuclei were segmented using the Cellpose 3 “cpsam” model (Stringer et al., 2021; Pachitariu et al., 2025). A nucleus was labeled EdU+ if its mean fluorescence intensity in the 647 channel was greater than the 60^th^ percentile for EdU signal across all nuclei. A nucleus from FUCCI tissue was labeled mAG+ if its mean fluorescence intensity in the 488 channel was greater than the 60^th^ percentile for mAG signal across all nuclei, and if its mean fluorescence intensity in the 594 channel was lower than the 60^th^ percentile for mCherry signal across all nuclei. One-way Wilcoxon tests were used to compare the proportion of actively cycling cells in each condition, with significance evaluated at a *p* < 0.05 threshold.

### Western blots (tissue preparation, protocol, antibody validation)

Brains from homeostatic animals were collected and lysed in cold RIPA lysis buffer (Thermo Scientific, #89900). Human recombinant PTN peptide (Gibco, #450-15) was resuspended in PBS to 20 ng μl^-1^. Lysate protein concentration was determined with a BCA assay. Samples of 50 μg and 25 μg total protein were prepared in NuPAGE LDS sample buffer (Invitrogen, #NP0007) then boiled at 95°C for 5 minutes. Protein ladder (Thermo Scientific, #26617), lysate, purified peptide, and a loading dye negative control were run on a 4-20% Novex™ Tris-Glycine mini protein gel (Invitrogen, #XP04202BOX) for 30 minutes at 200V. A wet transfer on a nitrocellulose membrane was prepared and run for 60 minutes at 20V. The membrane was blocked with 9% skim milk for 1 hour before incubation with a 1:1000 PTN primary antibody solution (Cell Signaling Technology, #54934) on a rocker overnight at 4°C. HRP-linked anti-rabbit secondary antibody (Cell Signaling Technology, #7074) incubation was performed for 1 hour at room temperature before staining with chemiluminescent substrate (Thermo Scientific, #34580) and imaging.

### Generating and genotyping Ptn crispant animals

*Ptn* crispants were generated using CRISPR/Cas9 according to previously described protocols (Duerr et al., 2025). Two sgRNAs were used:

*Ptn* sgRNA 2: CATCACCGGCTCCTGGCCAT

*Ptn* sgRNA 3: GTAGCGACCAGCGGTGACTG

Tail tips of F_0_ animals were pooled and subject to NGS-based genotyping, then analyzed using CRISPResso2 (Clement et al., 2019). The most highly edited male and female animals were bred to produce an F_1_ generation.

### DRG culturing, drug treatment, and neurite outgrowth quantification

Limb innervating DRGs from both the cervical and lumbar vertebrae were harvested from white *d/d* and F_2_ PTN mutant axolotls. 12 DRGs from both genotypes were used. Prior to plating, DRGs were kept in sterile 0.66X HBSS (Gibco, #14025-092) on ice. Individual DRGs were plated on 30 µL of partially solidified Geltrex (Gibco, #A40000467-03) in a cell culture grade 96-well plate. The Geltrex was allowed to solidify for an additional 15 minutes at room temperature prior to the addition of culture media (66% L-15 with L-Glutamine (Gibco, #21083), 8% FBS (Gibco, #A5209401), and 2% antibiotics (Sigma Aldrich, #P4333)). Cultures were kept in a sterile environment at ambient CO_2_ and room temperature for the duration of the experiment. At 3, 6, 9, and 13 days after plating, the cultures were supplemented with either a 100 ng mL^-1^ PTN peptide suspension or PBS vehicle as a control. DRGs were imaged using phase contrast on a Zeiss Axio Observer 7 with z-stacks covering the full focal range of each DRG 24 hours after plating (prior to supplementation), 9 days after plating (6 days after treatment initiated), and at 22 days after plating (19 days after treatment initiated and 9 days after treatment terminated).

Gamma correction (gamma = 1) was applied to all z-stacks in ImageJ, followed by a top hat filter with a 5 pixel radius and “light background” selected. A minimum intensity z-projection was then applied to each stack before inverting the lookup table. Images of DRGs were blinded, then assigned a score from 0-6 based on neurite growth. One-way Wilcoxon tests were used to compare the score distributions between each condition at a significance threshold *p* < 0.05.

## Acknowledgements

The authors thank Guoxin Rong for his assistance with microscopy, the Institute for Chemical Imaging of Living Systems for their expertise and imaging support, and Andre Bancu for blinding DRG images before scoring. We also thank the Ambystoma Genetic Stock Center for providing non-transgenic animals.

## Data availability

Bulk RNA-seq data have been deposited in the GEO database under accession code GSE353151. scRNA-seq data was accessed at NCBI SRA under accession code PRJNA589484 (Li et al., 2021) and GEO under accession code GSE255436 (Bhuiyan et al., 2024).

## Code availability

All code used to generate the axolotl ligand-receptor database can be accessed at https://github.com/Monaghan-Lab/build-axolotl-DB.

## Author contributions

M.N.M. and J.R.M. conceived the project. J.R.M. and S.R.V. obtained funding and supervised the project. M.N.M., N.L.C., and J.R.G. performed experiments. L.A.W. and W.X. assisted with Western blot and DRG culture method development, respectively. R.E.B. conceptualized early database creation. M.N.M., N.L.C., and L.A.W. analyzed the data. M.N.M. led the writing of the manuscript with input and approval from all authors.

---

**Fig. S1.**
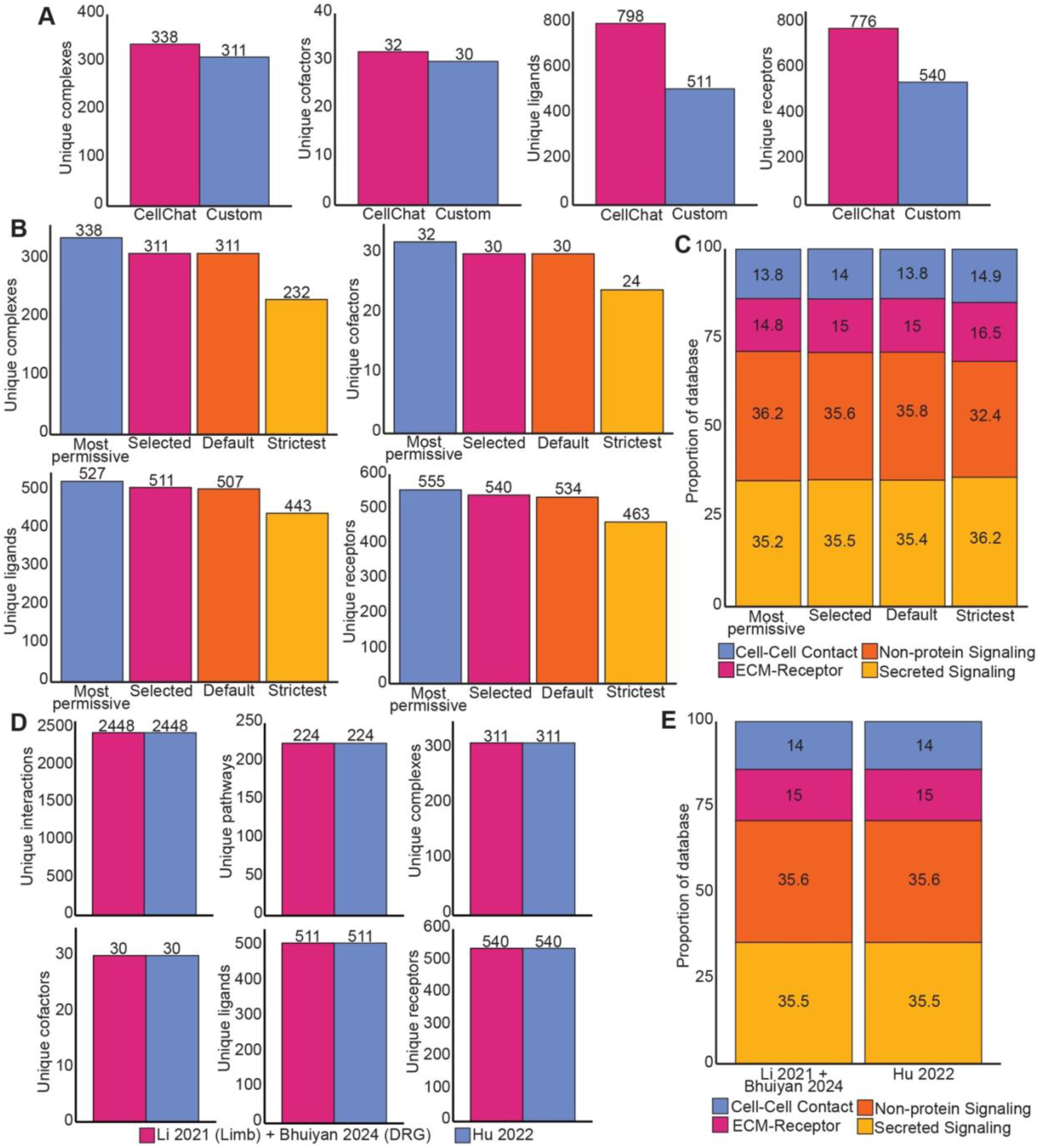
Further characterization of the axolotl ligand-receptor database. A) Left to right: the number of unique signaling complexes, cofactors, ligands, and receptors represented in the original human CellChat database and the axolotl database used in this manuscript. B) The number of unique signaling complexes, cofactors, ligands, and receptors represented in preparations of the axolotl ligand-receptor database using different parameters (see Methods). C) The signaling-type composition of different preparations of the axolotl ligand-receptor database. D) The number of unique interactions, pathways, signaling complexes, cofactors, ligands, and receptors represented in the axolotl ligand-receptor database prepared with unrelated single-cell RNAseq datasets, applying the same parameters used to assemble the database used in this manuscript. E) The signaling-type composition of axolotl ligand-receptor databases prepared using different single-cell RNAseq datasets.

**Fig. S2.**
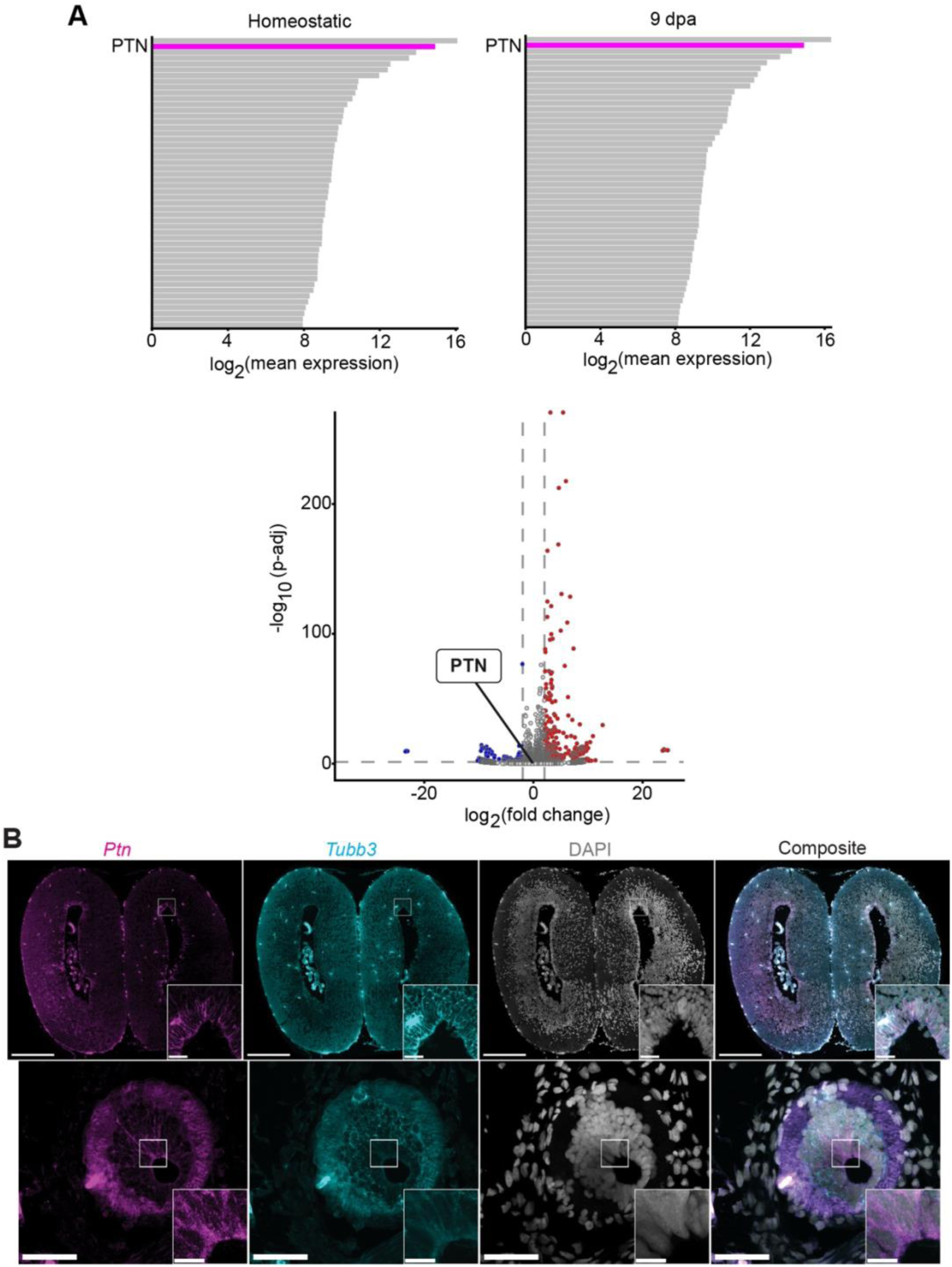
***Ptn* expression in bulk DRG tissue and the homeostatic CNS.** A) Top: Bar plots depicting the rank of *Ptn* by mean expression among all ligands secreted by DRGs innervating a homeostatic (left) or 9 dpa (right) limb. Bottom: Differential gene expression between DRGs innervating a homeostatic vs. 9 dpa limb. B) *Ptn* and *Tubb3* expression in the brain (top) and spinal cord (bottom). Scale bars for brain and insets: 500 and 50 μM. Scale bars for spine and insets: 100 and 20 μM.

**Fig. S3.**
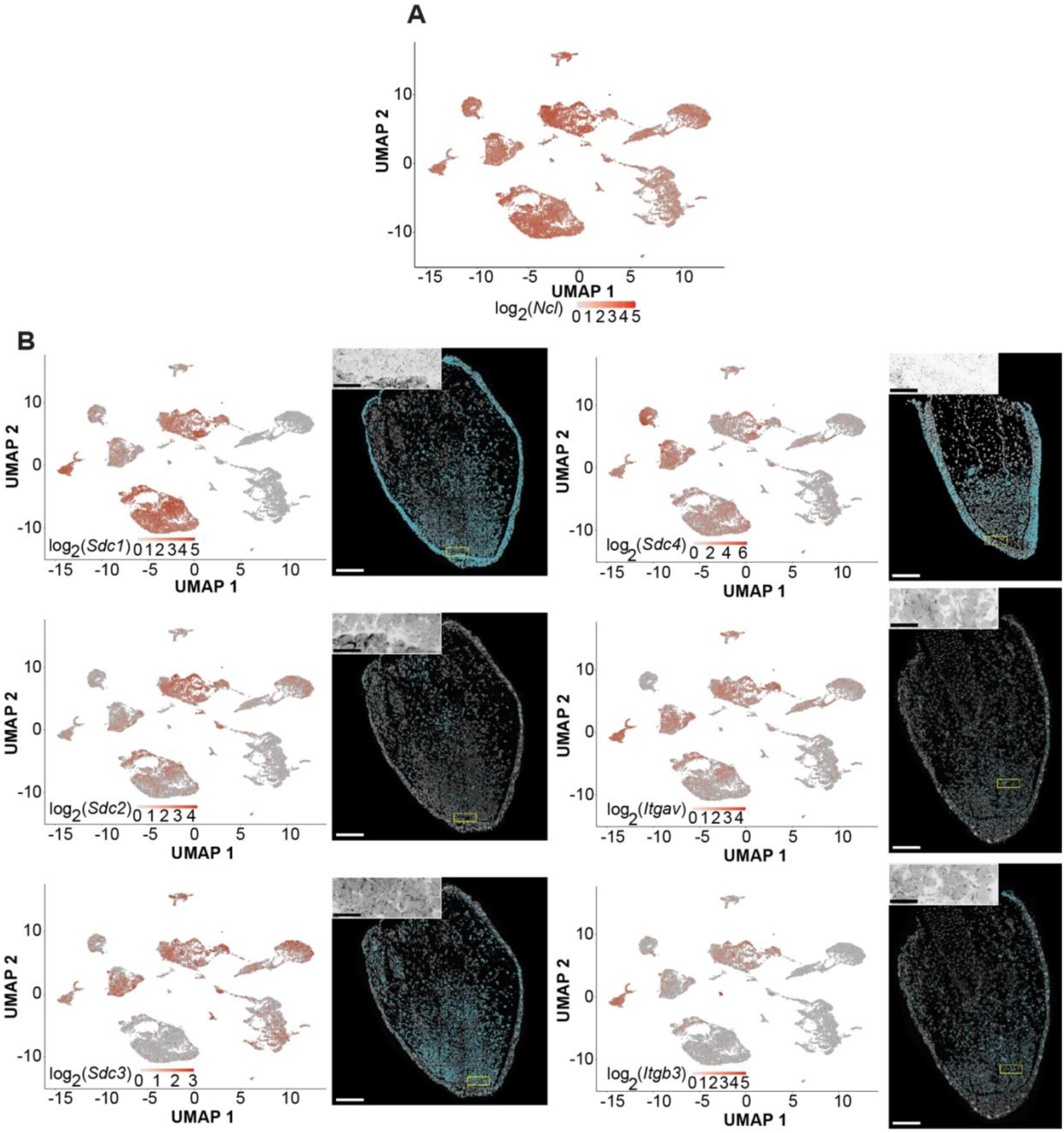
Expression of PTN receptors in the homeostatic DRG and regenerating limb. A) UMAP of *Ncl* expression, showing ubiquitous expression throughout the blastema and DRG. B) UMAPs (left) and FISH signal represented as pseudo-dots overlaid on DAPI channels (right) for *Sdc1*, *Sdc2*, *Sdc3*, *Sdc4*, *Itgav*, and *Itgb3*. Insets are raw FISH signal. Scale bars 250 μM and 50 μM in insets.

**Fig. S4.**
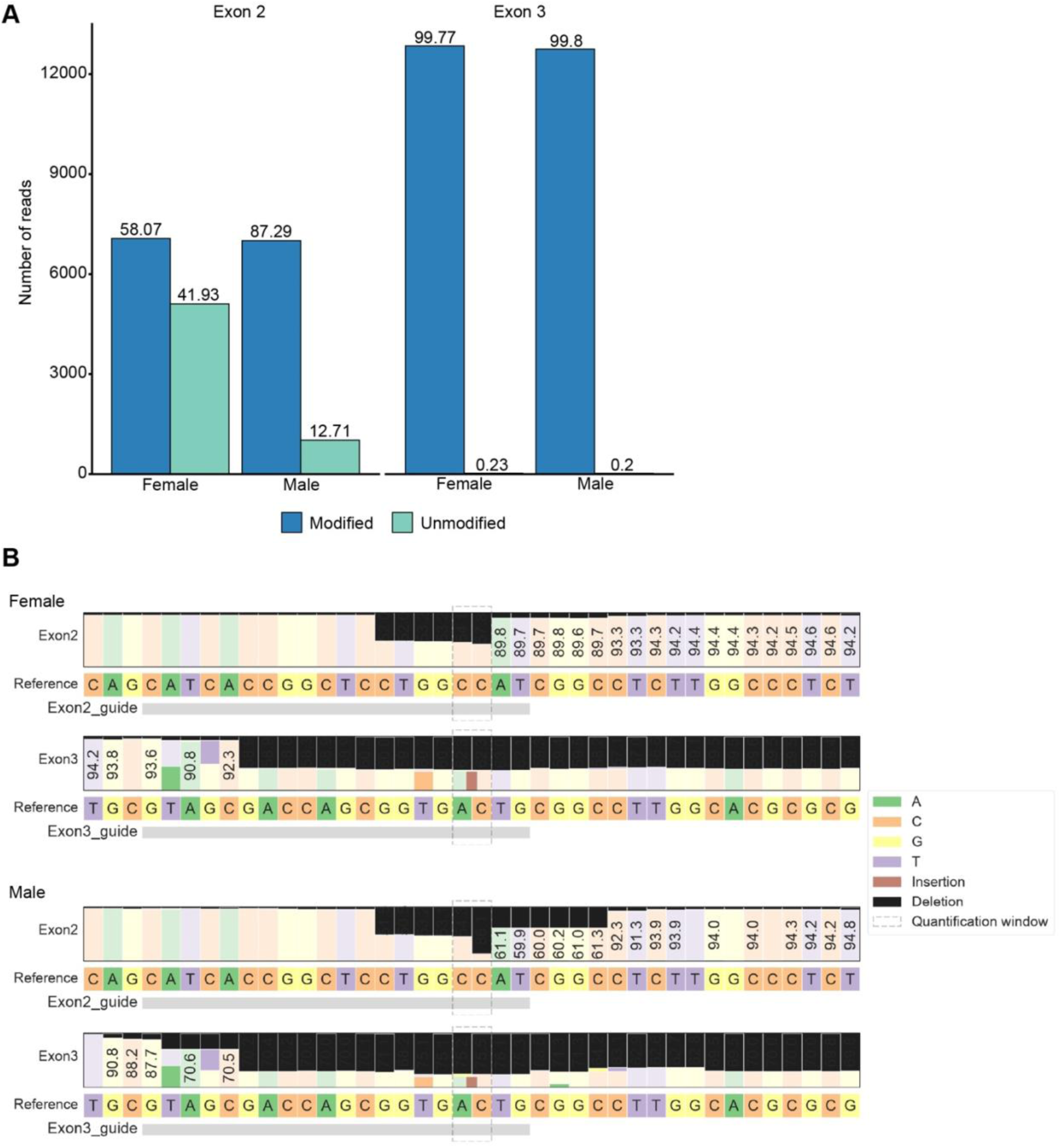
Editing statistics for F_0_ *Ptn* mutants bred for F_1_ generation. A) Number and percent of aligned reads that were modified and unmodified in the quantification window for Exon 2 and Exon 3 in the F_0_ female and male. B) Nucleotide distribution around Exon 2 and Exon 3 guides for the F_0_ female (top) and male (bottom). Deletions were the most frequently detected modification within the quantification window (box, dashed lines).

**Fig. S5.**
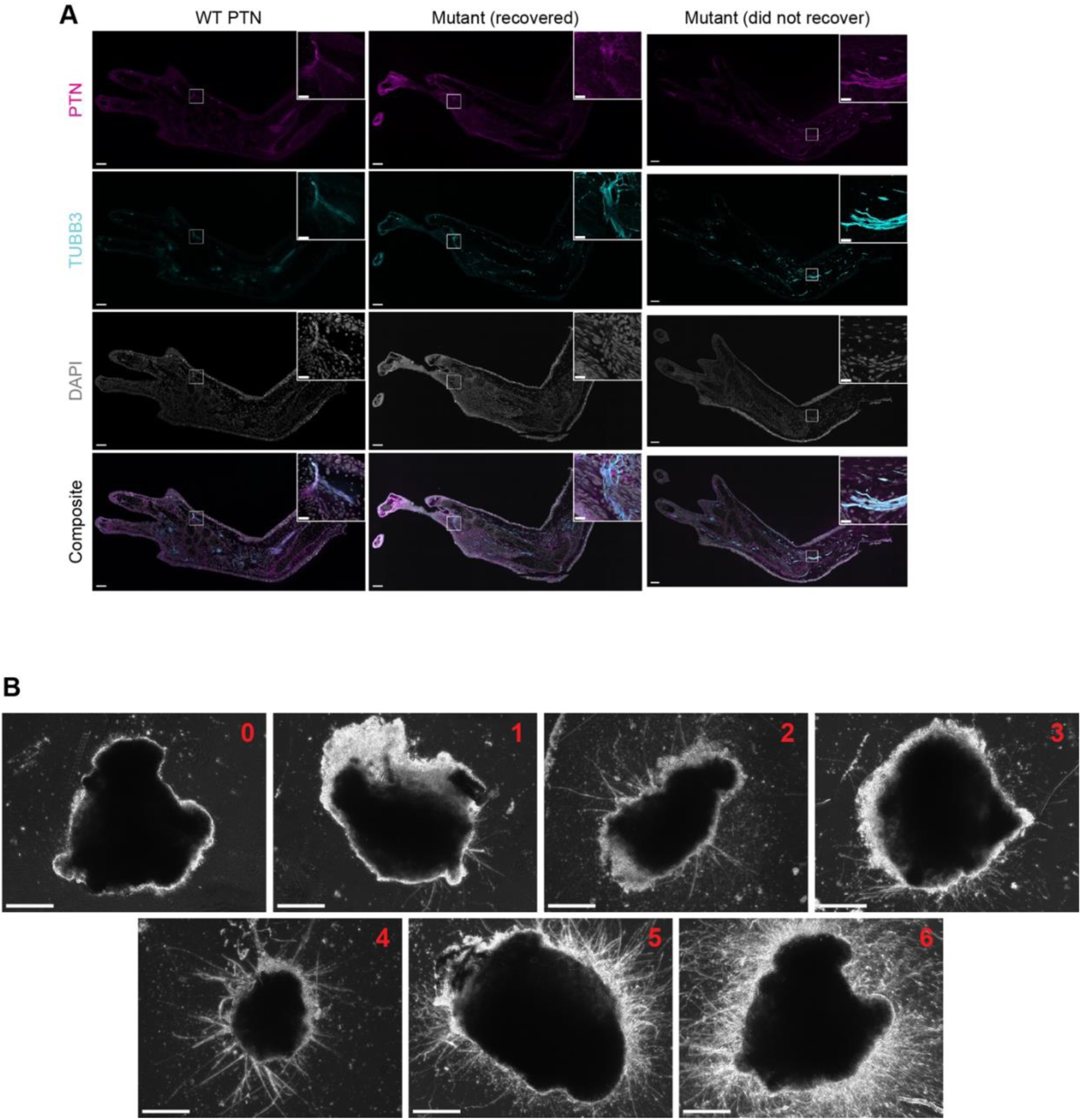
Assessment of neurite growth in WT *Ptn* animals and *Ptn* mutants. A) IHC for PTN and TUBB3 in 70 dpa innervated limbs from WT *Ptn* animals and *Ptn* mutants who did or did not recover from denervation, showing rich innervation in all conditions. B) Representative images of DRGs and their assigned neurite growth score. All scale bars 250 μm and inset scales 50 μm.

**Fig. S6.**
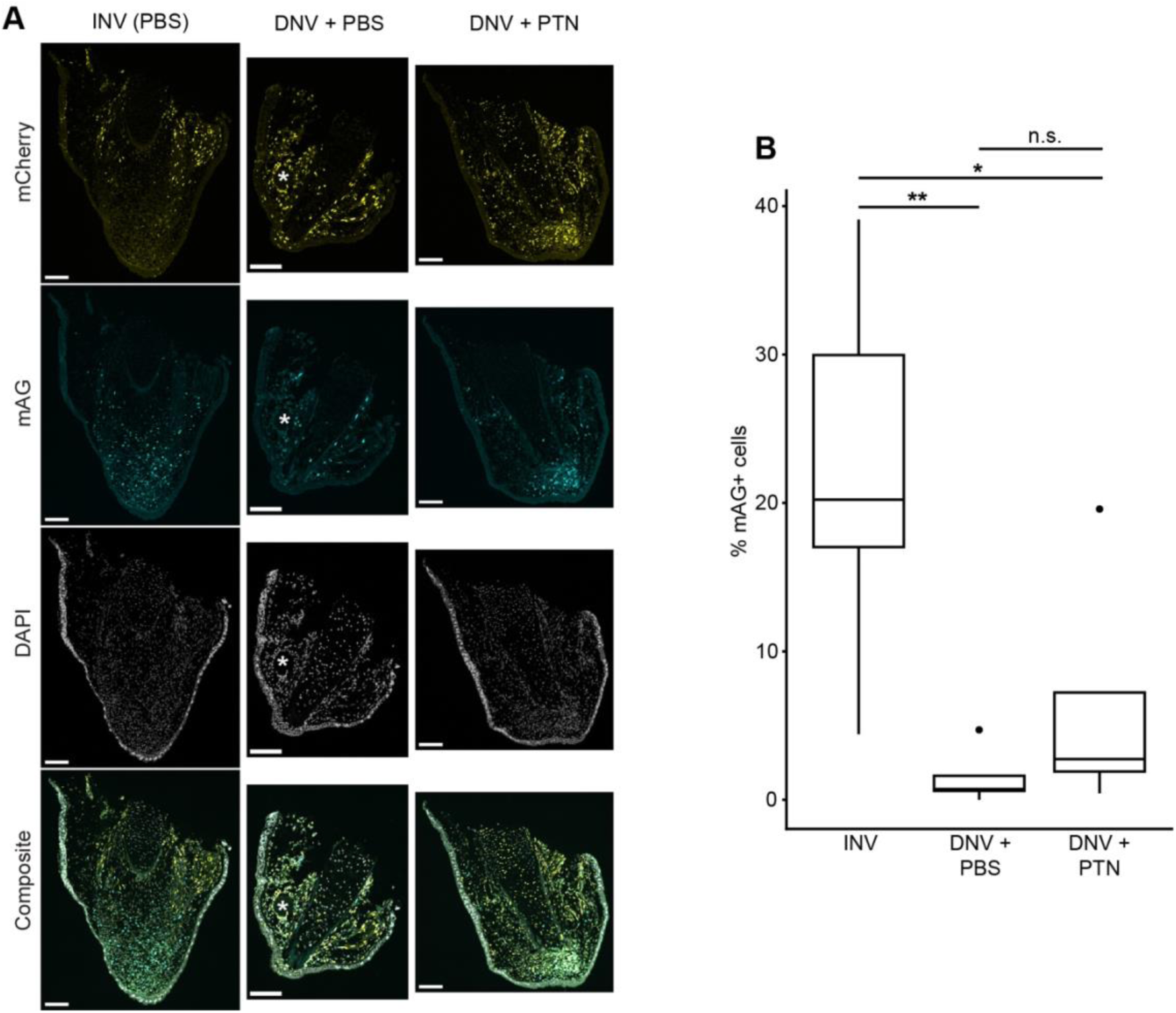
Rescue of cell cycling in denervated FUCCI animals supplemented with PTN. A) mCherry and mAG signal in FUCCI animals from innervated limbs, denervated limbs implanted with PBS-soaked control beads, and denervated limbs supplemented with PTN-soaked beads. * Indicates a visible bead. B) Quantification of mAG+ cells in each condition. INV *n* = 9; PBS *n* = 5, PTN *n* = 4. Boxplot whiskers were generated with the Tukey method. Statistical testing was performed with one-way Wilcox rank-sum tests (**; p < 0.005; *; *p* < 0.05. n.s.; not significant).

**Fig. S7.**
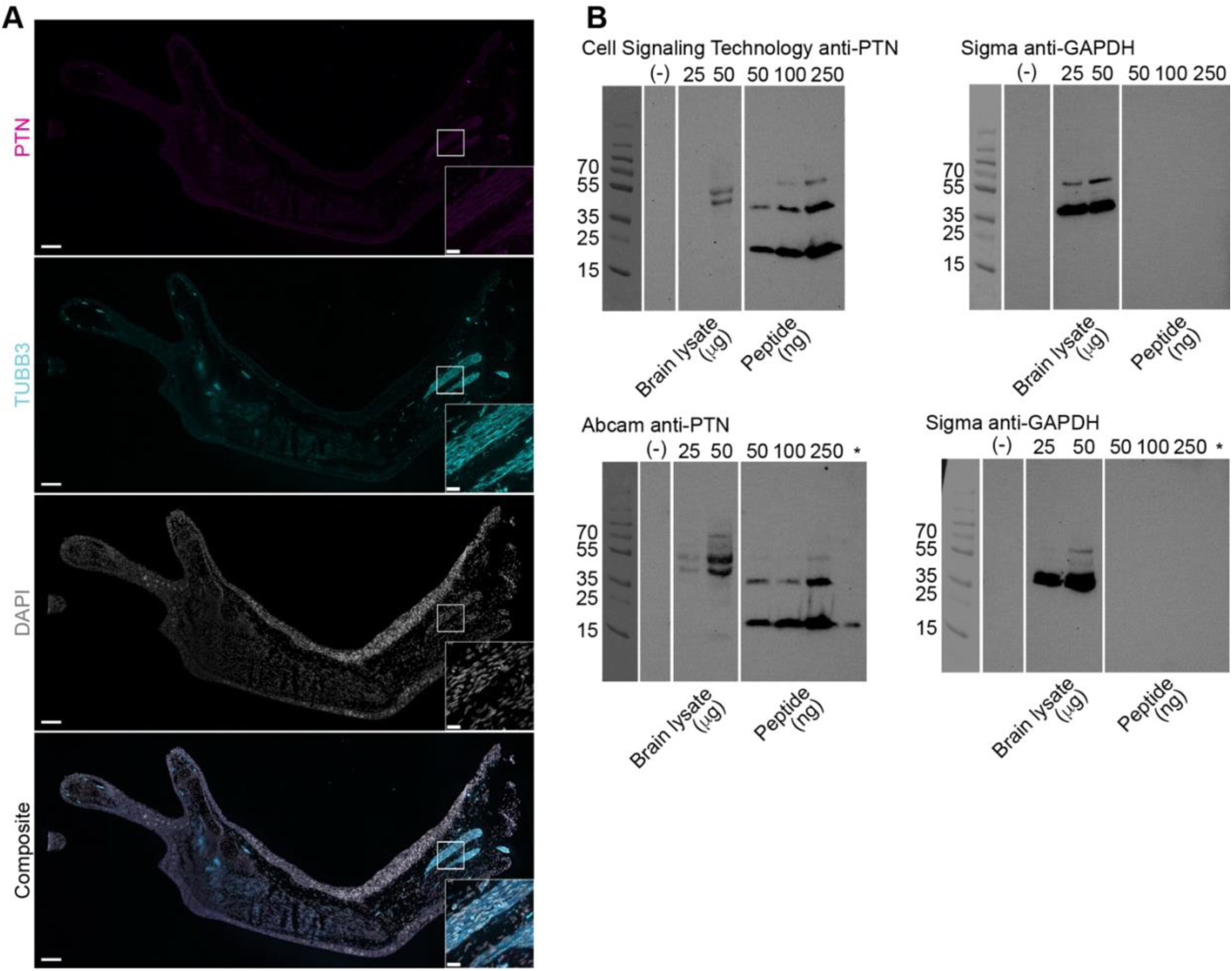
Validation of the PTN antibody. A) IHC on a mature limb in a wildtype PTN animal. Limb was incubated with rabbit anti-PTN and mouse anti-TUBB3 primary antibodies, but only goat anti-mouse IgG secondary antibody conjugated with Alexa-fluor 594. B) Western blots using Cell Signaling Technology anti-PTN #54934 (top) and Abcam anti-PTN #EPR3041 (bottom), and Sigma mouse anti-GAPDH #G8795 as a loading control (right blots). The 36 and 54 kDa bands likely represent PTN dimers and trimers, possibly the active forms *in vivo* (Bernard-Pierrot et al., 1999), whereas the lanes with reconstituted purified peptide are primarily comprised of the 18 kDa PTN monomer. (*: Lane containing minor spillover from adjacent well).

## Supplementary data

Table S1: Marker genes used to assign cell types.

Table S2: Biological processes represented by the ligands and receptors for NMF patterns corresponding to outgoing neuronal signaling pathways and incoming epithelial and connective tissue signaling pathways, respectively.

Table S3: Differential gene expression results between DRGs innervating homeostatic and 9 dpa limbs.

Table S4: FISH probe sequences.

