## Supplementary material for "Ligand-receptor analysis reveals putative nerve-derived signals supporting axolotl limb regeneration": Table S1

| **Cell_type** | **Primary_marker** |
| --- | --- |
| Connective_tissue | PRRX1-AMEX60DD201018450.1 |
| Endothelium | VWF-AMEX60DD201006542.1 |
| Epithelium | LOC115481530[nr]-KRT17[hs]-AMEX60DD301010094.1 |
| Macrophages | MARCO-AMEX60DD301056028.1 |
| Neuronal | TUBB3.L[nr]-TUBB3[hs]-AMEX60DD301017045.1 |
| Neutrophils | CEBPE-AMEX60DD201009576.1 |
| Osteoclasts | LOC115078508[nr]-CTSK[hs]-AMEX60DD201014744.1 |
| Satellite_cells | PAX7-AMEX60DD301052322.1 |
| Satellite_glia | GFAP-AMEX60DD201009861.1 |
| Schwann_cells | MPZ-AMEX60DD301015748.1 |
| T_cells | TCRA[hs]-AMEX60DD201008444.1 |
