## Supplementary material for "Ligand-receptor analysis reveals putative nerve-derived signals supporting axolotl limb regeneration": Table S2

### Biological processes represented by receptors for pathways associated with incoming connective tissue and epithelial signaling

| ID | Description | GeneRatio | BgRatio | RichFactor |
|---|---|---|---|---|
| GO:0098742 | cell-cell adhesion via plasma-membrane adhesion molecules | 51/202 | 280/18805 | 0.182142857 |
| GO:0036323 | vascular endothelial growth factor receptor-1 signaling pathway | 28/202 | 49/18805 | 0.571428571 |
| GO:0038109 | Kit signaling pathway | 28/202 | 52/18805 | 0.538461538 |
| GO:0031589 | cell-substrate adhesion | 46/202 | 361/18805 | 0.127423823 |
| GO:0007409 | axonogenesis | 48/202 | 459/18805 | 0.104575163 |
| GO:0008286 | insulin receptor signaling pathway | 29/202 | 176/18805 | 0.164772727 |
| GO:0042060 | wound healing | 39/202 | 450/18805 | 0.086666667 |
| GO:0051960 | regulation of nervous system development | 36/202 | 454/18805 | 0.079295154 |
| GO:0007416 | synapse assembly | 29/202 | 273/18805 | 0.106227106 |
| GO:0007369 | gastrulation | 25/202 | 202/18805 | 0.123762376 |
| GO:0018108 | peptidyl-tyrosine phosphorylation | 24/202 | 198/18805 | 0.121212121 |
| GO:0006935 | chemotaxis | 33/202 | 466/18805 | 0.070815451 |
| GO:0046718 | symbiont entry into host cell | 20/202 | 131/18805 | 0.152671756 |
| GO:0045216 | cell-cell junction organization | 23/202 | 222/18805 | 0.103603604 |
| GO:0001667 | ameboidal-type cell migration | 23/202 | 243/18805 | 0.094650206 |

Biological processes represented by receptors for pathways associated with incoming connective tissue and epithelial signaling

| | | | | |
|---|---|---|---|---|
| GO:0043410 | positive regulation of MAPK cascade | 30/202 | 464/18805 | 0.064655172 |
| GO:0001764 | neuron migration | 20/202 | 191/18805 | 0.104712042 |
| GO:0001503 | ossification | 28/202 | 458/18805 | 0.061135371 |
| GO:0060560 | developmental growth involved in morphogenesis | 21/202 | 238/18805 | 0.088235294 |
| GO:0034446 | substrate adhesion-dependent cell spreading | 15/202 | 101/18805 | 0.148514851 |
| GO:0033002 | muscle cell proliferation | 21/202 | 251/18805 | 0.083665339 |
| GO:0003205 | cardiac chamber development | 18/202 | 172/18805 | 0.104651163 |
| GO:0045937 | positive regulation of phosphate metabolic process | 28/202 | 493/18805 | 0.056795132 |
| GO:0016049 | cell growth | 27/202 | 492/18805 | 0.054878049 |
| GO:0050878 | regulation of body fluid levels | 24/202 | 388/18805 | 0.06185567 |
| GO:0007596 | blood coagulation | 18/202 | 241/18805 | 0.074688797 |
| GO:0040013 | negative regulation of locomotion | 23/202 | 421/18805 | 0.054631829 |
| GO:0050817 | coagulation | 18/202 | 246/18805 | 0.073170732 |
| GO:0035633 | maintenance of blood-brain barrier | 9/202 | 39/18805 | 0.230769231 |
| GO:0048771 | tissue remodeling | 16/202 | 192/18805 | 0.083333333 |
| GO:0048863 | stem cell differentiation | 18/202 | 256/18805 | 0.0703125 |
| GO:0003158 | endothelium development | 14/202 | 147/18805 | 0.095238095 |
| GO:0141091 | transforming growth factor beta receptor superfamily signaling pathway | 21/202 | 399/18805 | 0.052631579 |
| GO:0048638 | regulation of developmental growth | 19/202 | 327/18805 | 0.058103976 |
| GO:0051336 | regulation of hydrolase activity | 19/202 | 334/18805 | 0.056886228 |
| GO:0042698 | ovulation cycle | 10/202 | 75/18805 | 0.133333333 |
| GO:0003018 | vascular process in circulatory system | 17/202 | 278/18805 | 0.061151079 |
| GO:0044703 | multi-organism reproductive process | 15/202 | 211/18805 | 0.071090047 |
| GO:0022604 | regulation of cell morphogenesis | 16/202 | 247/18805 | 0.064777328 |
| GO:0030278 | regulation of ossification | 12/202 | 128/18805 | 0.09375 |

Biological processes represented by receptors for pathways associated with incoming connective tissue and epithelial signaling

| | | | | |
|---|---|---|---|---|
| GO:0007204 | positive regulation of cytosolic calcium ion concentration | 13/202 | 170/18805 | 0.076470588 |
| GO:0097305 | response to alcohol | 16/202 | 276/18805 | 0.057971014 |
| GO:0071260 | cellular response to mechanical stimulus | 9/202 | 74/18805 | 0.121621622 |
| GO:0001558 | regulation of cell growth | 19/202 | 410/18805 | 0.046341463 |
| GO:0046660 | female sex differentiation | 11/202 | 125/18805 | 0.088 |
| GO:0071496 | cellular response to external stimulus | 9/202 | 75/18805 | 0.12 |
| GO:0035296 | regulation of tube diameter | 12/202 | 156/18805 | 0.076923077 |
| GO:0008037 | cell recognition | 12/202 | 158/18805 | 0.075949367 |
| GO:1905475 | regulation of protein localization to membrane | 13/202 | 197/18805 | 0.065989848 |
| GO:0006909 | phagocytosis | 14/202 | 238/18805 | 0.058823529 |
| GO:0043524 | negative regulation of neuron apoptotic process | 12/202 | 171/18805 | 0.070175439 |
| GO:1902893 | regulation of miRNA transcription | 8/202 | 76/18805 | 0.105263158 |
| GO:0001666 | response to hypoxia | 15/202 | 316/18805 | 0.047468354 |
| GO:0043011 | myeloid dendritic cell differentiation | 5/202 | 20/18805 | 0.25 |
| GO:0002237 | response to molecule of bacterial origin | 16/202 | 379/18805 | 0.042216359 |
| GO:0010888 | negative regulation of lipid storage | 5/202 | 23/18805 | 0.217391304 |
| GO:0048511 | rhythmic process | 14/202 | 303/18805 | 0.04620462 |
| GO:2000628 | regulation of miRNA metabolic process | 8/202 | 92/18805 | 0.086956522 |
| GO:0001773 | myeloid dendritic cell activation | 5/202 | 29/18805 | 0.172413793 |
| GO:0032970 | regulation of actin filament-based process | 15/202 | 392/18805 | 0.038265306 |
| GO:0043954 | cellular component maintenance | 7/202 | 81/18805 | 0.086419753 |
| GO:0002697 | regulation of immune effector process | 15/202 | 414/18805 | 0.036231884 |
| GO:1902742 | apoptotic process involved in development | 5/202 | 40/18805 | 0.125 |
| GO:0170062 | nutrient storage | 7/202 | 97/18805 | 0.072164948 |
| GO:0007584 | response to nutrient | 9/202 | 169/18805 | 0.053254438 |
| GO:0022405 | hair cycle process | 7/202 | 100/18805 | 0.07 |
| GO:0071402 | cellular response to lipoprotein particle stimulus | 5/202 | 45/18805 | 0.111111111 |
| GO:0010712 | regulation of collagen metabolic process | 5/202 | 46/18805 | 0.108695652 |
| GO:0071372 | cellular response to follicle-stimulating hormone stimulus | 3/202 | 10/18805 | 0.3 |
| GO:0003012 | muscle system process | 15/202 | 467/18805 | 0.032119914 |
| GO:0071216 | cellular response to biotic stimulus | 11/202 | 273/18805 | 0.04029304 |
| GO:0043312 | neutrophil degranulation | 3/202 | 12/18805 | 0.25 |

Biological processes represented by receptors for pathways associated with incoming connective tissue and epithelial signaling

| | | | | |
| --- | --- | --- | --- | --- |
| GO:0014823 | response to activity | 6/202 | 83/18805 | 0.072289157 |
| GO:0001818 | negative regulation of cytokine production | 13/202 | 389/18805 | 0.033419023 |
| GO:0023061 | signal release | 15/202 | 497/18805 | 0.030181087 |
| GO:0060759 | regulation of response to cytokine stimulus | 9/202 | 201/18805 | 0.044776119 |
| GO:1902414 | protein localization to cell junction | 7/202 | 121/18805 | 0.05785124 |
| GO:0031128 | developmental induction | 4/202 | 33/18805 | 0.121212121 |
| GO:0002440 | production of molecular mediator of immune response | 9/202 | 231/18805 | 0.038961039 |
| GO:0097242 | amyloid-beta clearance | 4/202 | 41/18805 | 0.097560976 |
| GO:0086014 | atrial cardiac muscle cell action potential | 3/202 | 19/18805 | 0.157894737 |
| GO:0006816 | calcium ion transport | 13/202 | 447/18805 | 0.029082774 |
| GO:0050818 | regulation of coagulation | 5/202 | 76/18805 | 0.065789474 |
| GO:0060071 | Wnt signaling pathway, planar cell polarity pathway | 4/202 | 47/18805 | 0.085106383 |
| GO:0002347 | response to tumor cell | 4/202 | 50/18805 | 0.08 |
| GO:0042269 | regulation of natural killer cell mediated cytotoxicity | 4/202 | 53/18805 | 0.075471698 |
| GO:0090314 | positive regulation of protein targeting to membrane | 3/202 | 26/18805 | 0.115384615 |
| GO:0072538 | T-helper 17 type immune response | 4/202 | 55/18805 | 0.072727273 |
| GO:0007611 | learning or memory | 9/202 | 282/18805 | 0.031914894 |
| GO:0002821 | positive regulation of adaptive immune response | 6/202 | 136/18805 | 0.044117647 |
| GO:0042113 | B cell activation | 9/202 | 287/18805 | 0.031358885 |
| GO:0010927 | cellular component assembly involved in morphogenesis | 6/202 | 141/18805 | 0.042553191 |
| GO:0090132 | epithelium migration | 5/202 | 101/18805 | 0.04950495 |
| GO:0010644 | cell communication by electrical coupling | 3/202 | 32/18805 | 0.09375 |
| GO:0050670 | regulation of lymphocyte proliferation | 8/202 | 243/18805 | 0.032921811 |
| GO:0060371 | regulation of atrial cardiac muscle cell membrane depolarization | 2/202 | 10/18805 | 0.2 |
| GO:1904383 | response to sodium phosphate | 2/202 | 10/18805 | 0.2 |
| GO:0045684 | positive regulation of epidermis development | 3/202 | 34/18805 | 0.088235294 |
| GO:1901031 | regulation of response to reactive oxygen species | 2/202 | 11/18805 | 0.181818182 |
| GO:0043086 | negative regulation of catalytic activity | 9/202 | 306/18805 | 0.029411765 |
| GO:0006029 | proteoglycan metabolic process | 5/202 | 110/18805 | 0.045454545 |
| GO:0071604 | transforming growth factor beta production | 3/202 | 36/18805 | 0.083333333 |
| GO:0022600 | digestive system process | 5/202 | 112/18805 | 0.044642857 |

Biological processes represented by receptors for pathways associated with incoming connective tissue and epithelial signaling

| | | | | |
|---|---|---|---|---|
| GO:0030010 | establishment of cell polarity | 6/202 | 162/18805 | 0.037037037 |
| GO:0048103 | somatic stem cell division | 2/202 | 13/18805 | 0.153846154 |
| GO:0060732 | positive regulation of inositol phosphate biosynthetic process | 2/202 | 13/18805 | 0.153846154 |
| GO:0070294 | renal sodium ion absorption | 2/202 | 13/18805 | 0.153846154 |
| GO:0045923 | positive regulation of fatty acid metabolic process | 3/202 | 40/18805 | 0.075 |
| GO:0050708 | regulation of protein secretion | 8/202 | 273/18805 | 0.029304029 |
| GO:1904951 | positive regulation of establishment of protein localization | 9/202 | 331/18805 | 0.027190332 |
| GO:0015908 | fatty acid transport | 5/202 | 121/18805 | 0.041322314 |
| GO:1990845 | adaptive thermogenesis | 6/202 | 169/18805 | 0.035502959 |
| GO:0009410 | response to xenobiotic stimulus | 11/202 | 453/18805 | 0.024282561 |
| GO:0008202 | steroid metabolic process | 9/202 | 335/18805 | 0.026865672 |
| GO:0001508 | action potential | 6/202 | 177/18805 | 0.033898305 |
| GO:0030202 | heparin proteoglycan metabolic process | 2/202 | 17/18805 | 0.117647059 |
| GO:0031645 | negative regulation of nervous system process | 2/202 | 17/18805 | 0.117647059 |
| GO:0002832 | negative regulation of response to biotic stimulus | 5/202 | 135/18805 | 0.037037037 |
| GO:0002839 | positive regulation of immune response to tumor cell | 2/202 | 18/18805 | 0.111111111 |
| GO:0050746 | regulation of lipoprotein metabolic process | 2/202 | 18/18805 | 0.111111111 |
| GO:0046942 | carboxylic acid transport | 9/202 | 360/18805 | 0.025 |
| GO:0042053 | regulation of dopamine metabolic process | 2/202 | 19/18805 | 0.105263158 |
| GO:0001946 | lymphangiogenesis | 2/202 | 20/18805 | 0.1 |
| GO:0045618 | positive regulation of keratinocyte differentiation | 2/202 | 20/18805 | 0.1 |
| GO:0051580 | regulation of neurotransmitter uptake | 2/202 | 20/18805 | 0.1 |
| GO:0002269 | leukocyte activation involved in inflammatory response | 3/202 | 53/18805 | 0.056603774 |

Biological processes represented by receptors for pathways associated with incoming connective tissue and epithelial signaling

| FoldEnrichment | zScore | pvalue | p.adjust | qvalue |
| --- | --- | --- | --- | --- |
| 16.95641796 | 28.03138937 | 2.11E-48 | 7.16E-45 | 4.00E-45 |
| 53.19660537 | 38.12233561 | 3.44E-43 | 3.89E-40 | 2.17E-40 |
| 50.12757045 | 36.96586687 | 3.65E-42 | 2.07E-39 | 1.16E-39 |
| 11.86240092 | 21.71506758 | 3.29E-36 | 5.87E-34 | 3.28E-34 |
| 9.735326474 | 19.74349809 | 9.71E-34 | 1.50E-31 | 8.38E-32 |
| 15.33936206 | 19.91593527 | 3.41E-26 | 3.41E-24 | 1.91E-24 |
| 8.068151815 | 15.8140914 | 2.63E-24 | 2.55E-22 | 1.43E-22 |
| 7.381907794 | 14.34359113 | 3.74E-21 | 3.25E-19 | 1.82E-19 |
| 9.889112538 | 15.41657483 | 1.18E-20 | 1.01E-18 | 5.62E-19 |
| 11.52154201 | 15.66653301 | 1.51E-19 | 1.19E-17 | 6.67E-18 |
| 11.28412841 | 15.15902329 | 1.37E-18 | 1.04E-16 | 5.79E-17 |
| 6.592497769 | 12.7385579 | 6.09E-18 | 4.31E-16 | 2.41E-16 |
| 14.2128335 | 15.81329037 | 1.13E-17 | 7.65E-16 | 4.28E-16 |
| 9.644880029 | 13.50165036 | 2.52E-16 | 1.55E-14 | 8.68E-15 |
| 8.811371878 | 12.77107277 | 1.84E-15 | 1.06E-13 | 5.92E-14 |

| | | | | |
| --- | --- | --- | --- | --- |
| 6.019012462 | 11.40709535 | 2.63E-15 | 1.49E-13 | 8.32E-14 |
| 9.748069048 | 12.66246751 | 2.00E-14 | 1.04E-12 | 5.83E-13 |
| 5.691339876 | 10.59147436 | 9.73E-14 | 4.79E-12 | 2.68E-12 |
| 8.214181712 | 11.67115939 | 1.32E-13 | 6.24E-12 | 3.48E-12 |
| 13.82585041 | 13.46756013 | 2.29E-13 | 1.05E-11 | 5.88E-12 |
| 7.788746006 | 11.28280177 | 3.76E-13 | 1.68E-11 | 9.38E-12 |
| 9.742401566 | 12.00225627 | 4.29E-13 | 1.84E-11 | 1.03E-11 |
| 5.287289378 | 10.05188892 | 5.90E-13 | 2.39E-11 | 1.33E-11 |
| 5.108820333 | 9.623416178 | 3.53E-12 | 1.21E-10 | 6.77E-11 |
| 5.758395427 | 9.869070723 | 5.06E-12 | 1.70E-10 | 9.51E-11 |
| 6.953083275 | 9.692236708 | 1.28E-10 | 3.71E-09 | 2.07E-09 |
| 5.085898732 | 8.835231916 | 1.73E-10 | 4.95E-09 | 2.77E-09 |
| 6.811760444 | 9.561087338 | 1.79E-10 | 5.06E-09 | 2.83E-09 |
| 21.48324448 | 13.34303143 | 2.55E-10 | 7.00E-09 | 3.91E-09 |
| 7.757838284 | 9.807527475 | 2.83E-10 | 7.63E-09 | 4.26E-09 |
| 6.545676052 | 9.309439671 | 3.42E-10 | 9.00E-09 | 5.03E-09 |
| 8.866100896 | 9.976884594 | 6.60E-10 | 1.58E-08 | 8.82E-09 |
| 4.899687337 | 8.204381378 | 2.21E-09 | 4.57E-08 | 2.56E-08 |
| 5.40913495 | 8.38125587 | 2.67E-09 | 5.46E-08 | 3.05E-08 |
| 5.295769846 | 8.254263856 | 3.78E-09 | 7.47E-08 | 4.17E-08 |
| 12.41254125 | 10.31937551 | 7.39E-09 | 1.40E-07 | 7.80E-08 |
| 5.692802194 | 8.214126916 | 8.91E-09 | 1.65E-07 | 9.19E-08 |
| 6.618061095 | 8.551663137 | 9.23E-09 | 1.69E-07 | 9.46E-08 |
| 6.030384415 | 8.292650821 | 1.10E-08 | 2.00E-07 | 1.12E-07 |
| 8.727568069 | 9.141207719 | 1.36E-08 | 2.43E-07 | 1.36E-07 |

### Biological processes represented by receptors for pathways associated with incoming connective tissue and epithelial signaling

| | | | | |
|---|---|---|---|---|
| 7.118957484 | 8.351154352 | 3.91E-08 | 6.29E-07 | 3.52E-07 |
| 5.396757067 | 7.667792179 | 5.22E-08 | 8.02E-07 | 4.48E-07 |
| 11.32225047 | 9.270839956 | 9.63E-08 | 1.42E-06 | 7.95E-07 |
| 4.314114948 | 7.069991844 | 1.01E-07 | 1.48E-06 | 8.27E-07 |
| 8.192277228 | 8.407024296 | 1.07E-07 | 1.56E-06 | 8.73E-07 |
| 11.17128713 | 9.197016599 | 1.08E-07 | 1.58E-06 | 8.84E-07 |
| 7.161081493 | 8.051944837 | 1.24E-07 | 1.76E-06 | 9.83E-07 |
| 7.070434892 | 7.984600222 | 1.42E-07 | 1.97E-06 | 1.10E-06 |
| 6.143262803 | 7.561906326 | 2.20E-07 | 2.93E-06 | 1.64E-06 |
| 5.476121142 | 7.24150366 | 3.06E-07 | 3.94E-06 | 2.20E-06 |
| 6.53291645 | 7.573705865 | 3.37E-07 | 4.30E-06 | 2.40E-06 |
| 9.799374674 | 8.009596248 | 1.56E-06 | 1.65E-05 | 9.23E-06 |
| 4.419021807 | 6.387016143 | 1.75E-06 | 1.80E-05 | 1.01E-05 |
| 23.27351485 | 10.3850231 | 1.85E-06 | 1.89E-05 | 1.05E-05 |
| 3.930092218 | 6.004746442 | 3.58E-06 | 3.34E-05 | 1.87E-05 |
| 20.237839 | 9.619635109 | 3.91E-06 | 3.61E-05 | 2.02E-05 |
| 4.301375682 | 6.036931345 | 5.33E-06 | 4.76E-05 | 2.66E-05 |
| 8.095135601 | 7.108733248 | 6.64E-06 | 5.76E-05 | 3.22E-05 |
| 16.0506999 | 8.452077486 | 1.31E-05 | 0.000103735 | 5.80E-05 |
| 3.562272681 | 5.342141855 | 2.32E-05 | 0.000173135 | 9.68E-05 |
| 8.045165628 | 6.621306834 | 2.64E-05 | 0.000194524 | 0.000108712 |
| 3.372973167 | 5.087443963 | 4.34E-05 | 0.000296173 | 0.00016552 |
| 11.63675743 | 7.017368441 | 6.60E-05 | 0.000428374 | 0.000239402 |
| 6.718127998 | 5.883494775 | 8.44E-05 | 0.000529942 | 0.000296164 |
| 4.957671803 | 5.38537675 | 9.05E-05 | 0.000564127 | 0.000315269 |
| 6.516584158 | 5.7636912 | 0.000102388 | 0.000627632 | 0.000350759 |
| 10.34378438 | 6.539159954 | 0.000117279 | 0.000707421 | 0.000395351 |
| 10.1189195 | 6.452481514 | 0.000130442 | 0.000777015 | 0.000434244 |
| 27.92821782 | 8.875559905 | 0.000138617 | 0.000811625 | 0.000453586 |
| 2.990173214 | 4.5381897 | 0.00016573 | 0.000952318 | 0.000532214 |
| 3.751042687 | 4.771191191 | 0.000185949 | 0.001055496 | 0.000589877 |
| 23.27351485 | 8.042491952 | 0.000250127 | 0.001344037 | 0.000751131 |

| | | | | |
|---|---|---|---|---|
| 6.729691041 | 5.451342175 | 0.000270806 | 0.001450566 | 0.000810666 |
| 3.111112525 | 4.384275563 | 0.000310185 | 0.00163824 | 0.00091555 |
| 2.809679861 | 4.260580829 | 0.00032274 | 0.001691397 | 0.000945257 |
| 4.16839072 | 4.705902325 | 0.000332767 | 0.001730214 | 0.000966951 |
| 5.385606742 | 5.043090417 | 0.000334223 | 0.001730214 | 0.000966951 |
| 11.28412841 | 6.161387185 | 0.00041431 | 0.002087534 | 0.001166643 |
| 3.627041276 | 4.186291624 | 0.000905504 | 0.00407837 | 0.002279245 |
| 9.082347259 | 5.398536415 | 0.000958922 | 0.004296174 | 0.002400968 |
| 14.69906201 | 6.225292846 | 0.001042266 | 0.004602775 | 0.002572315 |
| 2.707433495 | 3.807099159 | 0.001129392 | 0.004937516 | 0.002759389 |
| 6.124609171 | 4.664655377 | 0.001355725 | 0.005747869 | 0.003212264 |
| 7.922898673 | 4.951684337 | 0.001606381 | 0.006677199 | 0.003731631 |
| 7.447524752 | 4.756952326 | 0.002022871 | 0.008158752 | 0.004559615 |
| 7.025966748 | 4.577730079 | 0.002508585 | 0.009848736 | 0.005504082 |
| 10.74162224 | 5.1795382 | 0.002646251 | 0.010247058 | 0.005726689 |
| 6.770477048 | 4.465825401 | 0.002873531 | 0.011051542 | 0.006176285 |
| 2.971087002 | 3.475233563 | 0.003523363 | 0.013048356 | 0.007292228 |
| 4.107090856 | 3.789415194 | 0.003531545 | 0.013050192 | 0.007293254 |
| 2.919325905 | 3.414302109 | 0.00395248 | 0.014264211 | 0.007971723 |
| 3.961449336 | 3.678076973 | 0.00421433 | 0.015017695 | 0.008392816 |
| 4.608616802 | 3.789165024 | 0.004687552 | 0.016411264 | 0.009171629 |
| 8.727568069 | 4.55890247 | 0.004815488 | 0.016662134 | 0.009311831 |
| 3.064825001 | 3.375851355 | 0.004851196 | 0.016662134 | 0.009311831 |
| 18.61881188 | 5.807173031 | 0.004881868 | 0.016662134 | 0.009311831 |
| 18.61881188 | 5.807173031 | 0.004881868 | 0.016662134 | 0.009311831 |
| 8.214181712 | 4.387247588 | 0.005719152 | 0.01896703 | 0.010599949 |
| 16.92619262 | 5.505642506 | 0.005924707 | 0.019309315 | 0.010791239 |
| 2.738060571 | 3.194190454 | 0.005968258 | 0.019402028 | 0.010843053 |
| 4.231548155 | 3.542040745 | 0.006705676 | 0.021341103 | 0.011926728 |
| 7.757838284 | 4.229098408 | 0.006717797 | 0.021341103 | 0.011926728 |
| 4.155984795 | 3.490709625 | 0.007225445 | 0.02244978 | 0.012546325 |

### Biological processes represented by receptors for pathways associated with incoming connective tissue and epithelial signaling

| | | | | |
| --- | --- | --- | --- | --- |
| 3.447928126 | 3.260675518 | 0.008180725 | 0.024938726 | 0.013937302 |
| 14.32216299 | 5.0069036 | 0.008284538 | 0.024941747 | 0.01393899 |
| 14.32216299 | 5.0069036 | 0.008284538 | 0.024941747 | 0.01393899 |
| 14.32216299 | 5.0069036 | 0.008284538 | 0.024941747 | 0.01393899 |
| 6.982054455 | 3.946529799 | 0.009009172 | 0.026908661 | 0.015038223 |
| 2.728031045 | 2.996960584 | 0.009522095 | 0.028267813 | 0.015797801 |
| 2.531258413 | 2.928810872 | 0.009733101 | 0.028543706 | 0.015951987 |
| 3.846861959 | 3.273659292 | 0.00991471 | 0.028929886 | 0.016167808 |
| 3.305114535 | 3.136669952 | 0.00995832 | 0.028978966 | 0.016195238 |
| 2.260562149 | 2.829964425 | 0.010051971 | 0.029226451 | 0.016333548 |
| 2.501034432 | 2.888610086 | 0.010472358 | 0.030344819 | 0.016958561 |
| 3.155730827 | 3.002668333 | 0.01230846 | 0.034431244 | 0.019242308 |
| 10.95224228 | 4.277740525 | 0.014043773 | 0.037982011 | 0.021226696 |
| 10.95224228 | 4.277740525 | 0.014043773 | 0.037982011 | 0.021226696 |
| 3.447928126 | 2.974422794 | 0.015348737 | 0.041139946 | 0.022991545 |
| 10.34378438 | 4.132754959 | 0.015688661 | 0.041397587 | 0.023135531 |
| 10.34378438 | 4.132754959 | 0.015688661 | 0.041397587 | 0.023135531 |
| 2.327351485 | 2.649763867 | 0.016088001 | 0.042385456 | 0.023687613 |
| 9.799374674 | 3.99871788 | 0.017411767 | 0.045043855 | 0.025173291 |
| 9.309405941 | 3.874259327 | 0.019211237 | 0.04866627 | 0.02719772 |
| 9.309405941 | 3.874259327 | 0.019211237 | 0.04866627 | 0.02719772 |
| 9.309405941 | 3.874259327 | 0.019211237 | 0.04866627 | 0.02719772 |
| 5.269475061 | 3.243380727 | 0.019303141 | 0.04866627 | 0.02719772 |

Biological processes represented by receptors for pathways associated with incoming connective tissue and epithelial signaling

| geneID |
| --- |
| ACVR1/TGFBR2/IL1RAP/ITGB1/ITGA3/ITGA5/ITGAL/ITGB2/ITGAM/CDH5/CDH11/CDH15/CDH4/CDH2/CDH1/CLDN11/DSG2/CADM3/NECTIN4/NECTIN1/NECTIN2/NTNG1/NTNG2/PTPRF/PLXNB2/PLXNB3/DSG4/CLDN1/CLDN3/PCDHA11/PCDHA8/PCDHGA1/PCDHGA10/PCDHGA12/PCDHGA2/PCDHGA3/PCDHGA5/PCDHGA6/PCDHGA7/CDH20/PCDHGB5/PCDHGB6/PCDHGC5/ADGRL3/FLRT3/UNC5D/PTPRD/PTP |
| EGFR/ERBB2/ERBB4/FGFR1/FGFR2/FGFR3/FGFR4/PDGFRA/PDGFRB/IGF1R/TEK/ALK/AXL/MERTK/TYRO3/EPHA1/EPHA2/EPHA3/EPHA4/EPHA5/EPHA7/EPHA8/EPHB2/EPHB1/EPHB3/EPHB4/NTRK3/NTRK2 |
| EGFR/ERBB2/ERBB4/FGFR1/FGFR2/FGFR3/FGFR4/PDGFRA/PDGFRB/IGF1R/TEK/ALK/AXL/MERTK/TYRO3/EPHA1/EPHA2/EPHA3/EPHA4/EPHA5/EPHA7/EPHA8/EPHB2/EPHB1/EPHB3/EPHB4/NTRK3/NTRK2 |
| FZD4/FZD7/ITGA1/ITGB1/ITGA10/ITGA11/ITGA2/ITGA2B/ITGB3/ITGA3/ITGA4/ITGB7/ITGA5/ITGA6/ITGB4/ITGA7/ITGA8/ITGA9/ITGAE/ITGAL/ITGB2/ITGAM/ITGAV/ITGB5/ITGB6/ITGB8/NRP1/BCR/MMP14/TEK/CD44/CDH11/SDC4/AXL/MERTK/TYRO3/CD36/DAG1/EPHA1/EPHA3/EPHB1/EPHB3/JAM3/NOTCH1/P4HB/PP |
| BMPR2/BMPR1B/ERBB2/FZD3/ITGB1/ITGA4/NRP1/NRP2/PLXND1/PLXNA3/PLXNA4/FGFR2/IGF1R/CDH11/PTPRZ1/EDNRA/DAG1/CDH4/CDH1/EPHA3/EPHA4/EPHA5/EPHA7/EPHA8/EPHB2/EPHB1/EPHB3/NECTIN1/NTNG1/NTNG2/NOTCH1/NOTCH2/NOTCH3/PLXNB1/PLXNB2/PLXNB3/FLRT2/FLRT3/UNC5A/UNC5B/UNC5C/UNC5D/PTPRS/DCC/DSCAM/NTRK2/ROBO1/ROBO2 |
| EGFR/ERBB2/ERBB4/FGFR1/FGFR2/FGFR3/FGFR4/PDGFRA/PDGFRB/IGF1R/TEK/NCL/ALK/AXL/MERTK/TYRO3/EPHA1/EPHA2/EPHA3/EPHA4/EPHA5/EPHA7/EPHA8/EPHB2/EPHB1/EPHB3/EPHB4/NTRK3/NTRK |
| GP1BA/GP1BB/GP5/GP9/TGFBR1/ERBB2/ERBB3/FZD6/FZD7/IL6ST/IL6R/ITGB1/ITGA2/ITGB3/ITGA5/ITGAV/ITGB5/ITGB6/PDGFRA/MCAM/TNFRSF12A/CD44/TLR4/SDC4/AXL/MERTK/TYRO3/CD36/DAG1/EPHB2/F11R/NOTCH2/OCLN/CLDN1/CLDN3/TBXA2R/PPARA/PPARD/PPARG |
| BMPR2/BMPR1A/EGFR/FZD3/FZD4/IL6ST/IL1RAP/ITGB1/NRP1/PLXND1/PLXNA3/PTPRZ1/DAG1/CDH4/CDH1/EPHA4/EPHA7/EPHB2/EPHB1/EPHB3/JAM2/NOTCH1/PLXNB1/PLXNB2/PLXNB3/FLRT1/FLRT2/FLRT3/PTPRD/PTPRS/DCC/DSCAM/NTRK2/ROBO1/ROBO2/CYSLTR1 |
| ERBB4/FZD5/IL1RAP/PLXND1/PLXNA1/PLXNA2/PLXNA3/PLXNA4/FGFR1/CDH2/CDH1/EPHA7/EPHB2/EPHB1/EPHB3/NECTIN1/NTNG2/PLXNB1/PLXNB2/PLXNB3/ADGRL3/FLRT1/FLRT2/FLRT3/PTPRD/PTPRS/D |
| ACVR1/ACVR2A/BMPR2/TGFBR2/BMPR1A/LRP5/FZD7/ITGB1/ITGA2/ITGB3/ITGA3/ITGA4/ITGA5/ITGB4/ITGA7/ITGA8/ITGB2/ITGAV/ITGB5/MMP14/FGFR1/FGFR2/DAG1/EPHA2/GJA1 |
| ACVR1/EGFR/ERBB2/ERBB4/IL6R/ITGB3/ITGA5/ITGB2/NRP1/PTPRC/FGFR1/FGFR2/FGFR3/FGFR4/PDGFRA/PDGFRB/IGF1R/ALK/CD36/EPHA1/EPHA3/EPHA4/EPHA7/EPHB2 |
| BMPR2/IL6R/ITGA1/ITGA2/ITGB3/ITGA9/ITGB2/ITGAV/NRP1/NRP2/CCN3/PLXNA3/PLXNA4/FGFR1/PDGFRA/PDGFRB/TNFRSF11A/EDNRB/EPHA2/EPHA7/EPHB1/JAM3/NOTCH1/PLXNB3/ADGRA2/FLRT2/FLRT3/UNC5C/NTRK3/DSCAM/ROBO1/ROBO2/CYSLTR1 |
| EGFR/ITGB1/ITGA2/ITGB3/ITGB7/ITGA5/ITGAV/ITGB5/ITGB6/NRP1/AXL/TYRO3/DAG1/EPHA2/F11R/NECTIN4/NECTIN1/NECTIN2/CLDN1/P4HB |
| TGFBR1/FZD5/CDH5/CDH11/CDH15/CDH4/CDH2/CDH1/CLDN11/DSG2/EPHA2/EPHA4/EPHB2/JAM3/F11R/NECTIN1/OCLN/GJA5/GJA1/GJC1/CLDN1/CLDN3/CDH20 |
| ACVR1/BMPR2/TGFBR2/ACVR1B/ACVR1C/ERBB4/LRP5/ITGB1/ITGA2/ITGB3/ITGA3/ITGA4/ITGB7/ITGB4/NRP1/NRP2/CCN3/SDC4/EDNRA/EDNRB/CDH2/GJA1/PPARD |

Biological processes represented by receptors for pathways associated with incoming connective tissue and epithelial signaling

| |
| --- |
| EGFR/ERBB2/ERBB4/FZD10/FZD7/IL6R/ITGA1/ITGB3/NRP1/PTPRC/FGFR1/FGFR2/FGFR3/FGFR4/PDGFRA/PDGFRB/IGF1R/TEK/LTBR/TNFRSF11A/CD44/TLR4/CD36/CDH2/EPHA8/NOTCH1/NOTCH2/NTRK3/NT |
| ERBB4/FZD3/ITGA3/NRP1/NRP2/PLXNA1/PLXNA3/FGFR1/AXL/TYRO3/NTNG1/NTNG2/PLXNB2/GJA1/ADGRL3/FLRT2/UNC5C/UNC5D/DCC/NTRK2 |
| ACVR1/ACVR2A/BMPR2/ACVR1B/BMPR1A/BMPR1B/EGFR/LRP5/FZD9/IL6ST/IL6R/ITGA11/CCN3/MMP14/FGFR2/FGFR3/TEK/TNFRSF11A/CDH11/SORT1/PTH1R/EPHA2/NOTCH1/PLXNB1/GJA1/PTGER4/VDR/PP |
| BMPR2/TGFBR2/ITGB1/ITGA4/NRP1/NRP2/PLXNA1/PLXNA3/PLXNA4/FGFR2/EDNRA/CDH4/CDH1/EPHA7/NOTCH1/FLRT1/FLRT3/PTPRS/DCC/DSCAM/ESR1 |
| FZD4/FZD7/ITGB3/ITGA4/ITGB7/ITGA8/ITGAV/NRP1/TEK/AXL/MERTK/TYRO3/EPHA1/EPHB3/P4HB |
| BMPR2/TGFBR1/BMPR1A/EGFR/ERBB4/IL6R/ITGA2/ITGB3/CCN3/FGFR1/FGFR2/PDGFRB/IGF1R/TLR4/EPHB1/NOTCH1/NOTCH3/GJA1/PTGIR/PPARD/PPARG |
| ACVR1/BMPR2/TGFBR1/TGFBR2/BMPR1A/FZD2/NRP1/NRP2/PLXND1/FGFR2/IGF1R/TEK/EDNRA/NOTCH1/NOTCH2/GJA5/ROBO1/ROBO2 |
| ACVR1/ACVR2A/EGFR/ERBB2/ERBB4/FZD7/IL6R/ITGB3/ITGA5/ITGA6/NRP1/PTPRC/FGFR1/FGFR3/PDGFRB/TEK/TNFRSF11A/TLR4/ADCYAP1R1/PTH1R/CD36/EPHA4/CLDN3/NTRK3/DSCAM/NTRK2/ROBO1/PPA |
| BMPR2/TGFBR1/TGFBR2/ACVR1B/EGFR/ERBB2/ITGB1/ITGA4/NRP1/NRP2/PLXNA1/CCN3/PLXNA3/PLXNA4/MMP14/EDNRA/CDH4/CDH1/EPHA7/GJA1/FLRT1/FLRT3/PTPRS/DCC/DSCAM/PPARA/PPARD |
| GP1BA/GP1BB/GP5/GP9/EGFR/ERBB4/FZD6/IL6ST/IL6R/ITGA2/ITGB3/PDGFRA/TLR4/EDNRB/AXL/MERTK/TYRO3/CD36/EPHB2/F11R/GJA5/GJA1/TBXA2R/VDR |
| GP1BA/GP1BB/GP5/GP9/FZD6/IL6ST/IL6R/ITGA2/ITGB3/PDGFRA/TLR4/AXL/MERTK/TYRO3/CD36/EPHB2 |
| TGFBR1/ACVR1C/BMPR1A/ERBB4/NRP1/CCN3/PLXNA3/BCR/CDH11/DAG1/CDH1/EPHA1/EPHA4/NOTCH1/PLXNB3/GJA1/CLDN3/ROBO1/ROBO2/PTGER4/TBXA2R/PPARD/PPARG |
| GP1BA/GP1BB/GP5/GP9/FZD6/IL6ST/IL6R/ITGA2/ITGB3/PDGFRA/TLR4/AXL/MERTK/TYRO3/CD36/EPHB2 |
| ITGB1/CDH5/JAM3/F11R/JAM2/OCLN/GJA1/CLDN1/CLDN3 |
| BMPR2/EGFR/LRP5/ITGB3/BCR/MMP14/TNFRSF11A/TNFRSF11B/EDNRA/AXL/PTH1R/EPHA2/NOTCH2/G |
| ACVR1/BMPR2/TGFBR2/BMPR1A/ERBB4/LRP6/ITGB1/NRP1/NRP2/PTPRC/FGFR1/FGFR2/PDGFRA/EDNRA/EDNRB/CDH2/NOTCH1/ESR1 |
| ACVR1/BMPR2/FZD2/FZD4/NRP1/CDH5/EDNRA/EDNRB/F11R/NOTCH1/GJA5/CLDN1/CLDN3/PTPRS |
| ACVR1/ACVR2A/BMPR2/TGFBR1/TGFBR2/ACVR1B/ACVR1C/BMPR1A/BMPR1B/ITGA3/ITGA8/ITGB5/ITGB6/ITGB8/CDH5/NOTCH1/NOTCH2/GLG1/DSG4/PPARA/PPARG |
| BMPR2/TGFBR1/BMPR1A/ERBB4/NRP1/PLXNA3/PLXNA4/FGFR1/FGFR2/FGFR3/CDH4/CDH1/EPHA7/NOTCH1/PTPRS/DCC/DSCAM/PPARA/PPARD |
| ITGB1/ITGA6/BCR/FGFR1/FGFR2/FGFR3/SORT1/EPHA1/EPHA2/EPHA3/EPHA4/EPHA5/EPHB3/PLXNB1/PLXNB2/PLXNB3/CLDN3/NTRK3/NTRK2 |
| BMPR1B/EGFR/FZD4/PDGFRA/IGF1R/AXL/TYRO3/NOTCH1/ROBO2/ESR1 |
| BMPR2/EGFR/ITGA1/ITGB1/ITGA4/ITGA9/BCR/TEK/CDH5/EDNRA/EDNRB/CD36/OCLN/GJA5/CYSLTR1/T |
| ACVR2A/BMPR2/ACVR1B/ACVR1C/ITGA2/ITGB3/ITGA3/ITGA5/ITGB4/DSG2/GJA1/PTGFR/VDR/ESR1/PPA |
| FZD4/ITGA7/ITGB2/PLXND1/CD44/DAG1/EPHA4/EPHB2/F11R/NTNG1/NTNG2/PLXNB1/PLXNB2/PLXNB3 |
| ACVR1/ACVR2A/BMPR2/ACVR1B/BMPR1A/BMPR1B/FZD9/CCN3/NOTCH1/GJA1/PTGER4/VDR |

Biological processes represented by receptors for pathways associated with incoming connective tissue and epithelial signaling

| |
|---|
| LRP6/ITGAV/EDNRA/EDNRB/ADCYAP1R1/CD36/CYSLTR1/PTGFR/PTGER3/PTGER4/PTGIR/TBXA2R/ESR1 |
| TGFBR1/TGFBR2/LRP6/PTPRC/FGFR2/IGF1R/TNFRSF11A/ADCYAP1R1/DAG1/CDH1/CLDN1/CLDN3/PTGFR/PTGER4/TBXA2R/PPARA |
| EGFR/ITGA2/ITGB3/IGF1R/LTBR/TLR4/DAG1/F11R/PTGER4 |
| BMPR2/TGFBR1/ACVR1B/EGFR/ERBB2/NRP1/CCN3/PLXNA3/PLXNA4/MMP14/CDH4/CDH1/EPHA7/GJA1/PTPRS/DCC/DSCAM/PPARA/PPARD |
| BMPR1B/FZD4/MMP14/PDGFRA/ADCYAP1R1/AXL/MERTK/TYRO3/NOTCH1/ROBO2/ESR1 |
| EGFR/ITGA2/ITGB3/IGF1R/LTBR/TLR4/DAG1/F11R/PTGER4 |
| BMPR2/EGFR/ITGA1/ITGB1/ITGA4/ITGA9/EDNRA/EDNRB/GJA5/CYSLTR1/TBXA2R/PPARD |
| NRP1/PLXND1/CD36/EPHA3/EPHA4/EPHB2/EPHB1/EPHB3/CD226/DSCAM/ROBO1/ROBO2 |
| EGFR/ERBB2/FZD9/ITGB1/ITGA3/ITGB2/ITGAM/MMP14/DAG1/CDH2/EPHA2/EPHA3/EPHB2 |
| ITGB1/ITGA2/ITGB3/ITGAL/ITGB2/ITGAM/ITGAV/BCR/PTPRC/TLR4/AXL/MERTK/TYRO3/CD36 |
| ERBB3/FZD9/IL6ST/NRP1/PLXND1/PTPRZ1/AXL/TYRO3/EPHA4/PCDHGC5/UNC5B/NTRK2 |
| BMPR1A/EGFR/NOTCH2/NOTCH3/ESR1/PPARA/PPARD/PPARG |
| FZD4/ITGA2/MMP14/FGFR2/TEK/EDNRA/EPHA4/NOTCH1/CLDN3/PTPRD/P4HB/CYSLTR1/PPARA/PPARD |
| TGFBR2/ITGB6/ITGB8/LTBR/NOTCH2 |
| FZD5/BCR/FGFR2/TNFRSF11A/TLR4/EDNRB/AXL/CD36/EPHB2/NOTCH1/CLDN1/PTGFR/PTGER4/PTGIR/ |
| ITGB3/ITGAV/PPARA/PPARD/PPARG |
| BMPR1B/EGFR/FZD4/PDGFRA/IGF1R/TNFRSF11A/AXL/TYRO3/NOTCH1/NTRK2/ROBO2/ESR1/PPARA/PP |
| BMPR1A/EGFR/NOTCH2/NOTCH3/ESR1/PPARA/PPARD/PPARG |
| TGFBR2/ITGB6/ITGB8/LTBR/NOTCH2 |
| TGFBR1/FZD10/ITGB3/NRP1/PDGFRA/PDGFRB/SDC4/DSG2/EPHA1/EPHA3/EPHA5/JAM3/F11R/GJA5/PT |
| ITGB3/ITGA3/PLXNA4/IGF1R/SORT1/CLDN1/CLDN3 |
| FZD5/IL1R1/ITGB2/ITGAM/BCR/PTPRC/CD22/TLR4/AXL/CD36/EPHB2/NECTIN4/NECTIN2/TIGIT/CD226 |
| LRP5/FZD5/NOTCH1/ROBO2/VDR |
| ACVR1C/ITGB3/ITGAV/CD36/PPARA/PPARD/PPARG |
| EGFR/ITGA2/IGF1R/TNFRSF11B/TBXA2R/VDR/PPARA/PPARD/PPARG |
| ACVR1B/EGFR/FZD3/FZD6/FGFR2/NOTCH1/DSG4 |
| ITGB1/ITGB2/TLR4/CD36/PPARG |
| IL6R/ITGB1/ITGA2/NOTCH1/PPARD |
| EDNRA/EPHA8/NOTCH1 |
| IL6ST/ITGA2/EDNRA/EDNRB/DAG1/DSG2/NOTCH1/GJA5/GJA1/GJC1/LTB4R/PTGER3/TBXA2R/PPARA/PP |
| FZD5/BCR/TLR4/EDNRB/AXL/CD36/EPHB2/NOTCH1/NOTCH2/TBXA2R/PPARD |
| ITGB2/ITGAM/BCR |

Biological processes represented by receptors for pathways associated with incoming connective tissue and epithelial signaling

| |
| --- |
| ITGB1/ITGA2/ITGB3/ITGA5/DAG1/PPARD |
| IL6R/PTPRC/FGFR1/IL1R2/TLR4/AXL/MERTK/EPHA2/EPHB2/TIGIT/PTPRS/PTGER4/PPARA |
| ACVR1C/EGFR/LRP5/FZD4/CCN3/FGFR1/TNFRSF11A/EDNRB/SV2A/SV2B/SV2C/EPHA5/GJA1/PPARD/P |
| IL6ST/IL1R1/PTPRC/IL1R2/TNFRSF11B/TLR4/AXL/ROBO1/PPARG |
| ERBB2/ERBB4/CDH5/DAG1/JAM3/F11R/NECTIN1 |
| FZD5/FGFR1/ROBO1/ROBO2 |
| FZD5/IL1R1/PTPRC/CD22/TLR4/AXL/CD36/EPHB2/CD226 |
| ITGB2/ITGAM/IGF1R/CD36 |
| GJA5/GJA1/GJC1 |
| GP1BA/GP1BB/GP5/GP9/ITGB3/ITGAV/PTPRC/PDGFRB/EDNRA/EDNRB/ADCYAP1R1/CYSLTR1/VDR |
| GP1BA/PDGFRA/CD36/EPHB2/TBXA2R |
| FZD2/FZD3/FZD6/FZD7 |
| NECTIN2/CD226/NOTCH1/NOTCH2 |
| NECTIN4/NECTIN2/TIGIT/CD226 |
| ERBB2/ITGB2/ITGAM |
| IL6ST/IL6R/EPHB2/NOTCH1 |
| EGFR/FZD9/ITGB1/ITGA3/ITGA5/ITGA8/PTPRZ1/EPHB2/NTRK2 |
| FZD5/IL6ST/IL1R1/PTPRC/NECTIN2/CD226 |
| FZD9/ITGB1/ITGA4/PTPRC/CD22/MMP14/TLR4/EPHB2/NOTCH2 |
| ITGB1/ITGB4/PDGFRA/PDGFRB/DAG1/NECTIN2 |
| BMPR2/TGFBR2/ITGA2/ITGA3/PPARD |
| GJA5/GJA1/GJC1 |
| TGFBR2/ERBB2/IL6ST/PTPRC/CD22/TLR4/SDC4/EPHB2 |
| GJA5/GJA1 |
| FGFR1/EDNRB |
| NOTCH1/VDR/PPARD |
| ADCYAP1R1/CD36 |
| LRP5/LRP6/PTPRC/EDNRB/SORT1/EPHA1/EPHB2/NOTCH1/PLXNB3 |
| BMPR2/BMPR1B/EDNRA/EDNRB/PPARD |
| BMPR1A/ITGAV/ITGB6 |
| TLR4/CD36/F11R/PTGER3/VDR |

Biological processes represented by receptors for pathways associated with incoming connective tissue and epithelial signaling

| |
| --- |
| ITGB1/IGF1R/CDH5/EPHB1/JAM3/GJA1 |
| FZD7/NOTCH1 |
| ADCYAP1R1/PTH1R |
| EDNRA/EDNRB |
| PPARA/PPARD/PPARG |
| ACVR1C/EGFR/LRP5/CCN3/TLR4/EPHA5/PPARD/PPARG |
| EGFR/ERBB2/FZD5/ITGB2/ITGAM/TLR4/CDH1/PPARD/PPARG |
| TNFRSF11A/CD36/PPARA/PPARD/PPARG |
| IGF1R/TLR4/PTH2R/CD36/NOTCH1/GJA1 |
| TGFBR2/EGFR/FZD3/ITGA2/ITGB3/ITGA3/TNFRSF11B/ADCYAP1R1/CDH1/TBXA2R/NR1I2 |
| LRP5/FGFR1/FGFR4/PDGFRA/IGF1R/EDNRB/ESR1/NR1I2/PPARD |
| CD36/DSG2/GJA5/GJA1/GJC1/NTRK2 |
| EDNRA/EDNRB |
| CCN3/JAM2 |
| TYRO3/NECTIN4/NECTIN2/TIGIT/PPARG |
| NECTIN2/CD226 |
| ITGB3/ITGAV |
| ITGB1/TNFRSF11A/SV2A/CD36/GJA1/NTRK2/PPARA/PPARD/PPARG |
| ITGB2/ITGAM |
| BMPR2/EPHA2 |
| NOTCH1/VDR |
| ITGB1/ITGB3 |
| ITGB2/ITGAM/PTPRC |

Biological processes represented by receptors for pathways associated with incoming connective tissue and epithelial signaling

| Count |
| --- |
| 51 |
| 28 |
| 28 |
| 46 |
| 48 |
| 29 |
| 39 |
| 36 |
| 29 |
| 25 |
| 24 |
| 33 |
| 20 |
| 23 |
| 23 |

Biological processes represented by receptors for pathways associated with incoming connective tissue and epithelial signaling

| |
| --- |
| 30 |
| 20 |
| 28 |
| 21 |
| 15 |
| 21 |
| 18 |
| 28 |
| 27 |
| 24 |
| 18 |
| 23 |
| 18 |
| 9 |
| 16 |
| 18 |
| 14 |
| 21 |
| 19 |
| 19 |
| 10 |
| 17 |
| 15 |
| 16 |
| 12 |

Biological processes represented by receptors for pathways associated with incoming connective tissue and epithelial signaling

| |
|---|
| 13 |
| 16 |
| 9 |
| 19 |
| 11 |
| 9 |
| 12 |
| 12 |
| 13 |
| 14 |
| 12 |
| 8 |
| 15 |
| 5 |
| 16 |
| 5 |
| 14 |
| 8 |
| 5 |
| 15 |
| 7 |
| 15 |
| 5 |
| 7 |
| 9 |
| 7 |
| 5 |
| 5 |
| 3 |
| 15 |
| 11 |
| 3 |

Biological processes represented by receptors for pathways associated with incoming connective tissue and epithelial signaling

| |
| --- |
| 6 |
| 13 |
| 15 |
| 9 |
| 7 |
| 4 |
| 9 |
| 4 |
| 3 |
| 13 |
| 5 |
| 4 |
| 4 |
| 4 |
| 3 |
| 4 |
| 9 |
| 6 |
| 9 |
| 6 |
| 5 |
| 3 |
| 8 |
| 2 |
| 2 |
| 3 |
| 2 |
| 9 |
| 5 |
| 3 |
| 5 |

Biological processes represented by receptors for pathways associated with incoming connective tissue and epithelial signaling

| |
| --- |
| 6 |
| 2 |
| 2 |
| 2 |
| 3 |
| 8 |
| 9 |
| 5 |
| 6 |
| 11 |
| 9 |
| 6 |
| 2 |
| 2 |
| 5 |
| 2 |
| 2 |
| 9 |
| 2 |
| 2 |
| 2 |
| 2 |
| 3 |

### Biological processes represented by outgoing ligands for pathways associated with neuronal signaling

| ID | Description | GeneRatio | BgRatio | RichFactor |
| --- | --- | --- | --- | --- |
| GO:0098742 | cell-cell adhesion via plasma-membrane adhesion molecules | 41/122 | 280/18805 | 0.146428571 |
| GO:0007409 | axonogenesis | 32/122 | 459/18805 | 0.069716776 |
| GO:0008543 | fibroblast growth factor receptor signaling pathway | 19/122 | 135/18805 | 0.140740741 |
| GO:0050803 | regulation of synapse structure or activity | 25/122 | 321/18805 | 0.07788162 |
| GO:0051963 | regulation of synapse assembly | 20/122 | 169/18805 | 0.118343195 |
| GO:0051960 | regulation of nervous system development | 28/122 | 454/18805 | 0.061674009 |
| GO:0043410 | positive regulation of MAPK cascade | 21/122 | 464/18805 | 0.045258621 |
| GO:0006935 | chemotaxis | 19/122 | 466/18805 | 0.040772532 |
| GO:0060560 | developmental growth involved in morphogenesis | 14/122 | 238/18805 | 0.058823529 |
| GO:0048638 | regulation of developmental growth | 14/122 | 327/18805 | 0.042813456 |
| GO:0030534 | adult behavior | 10/122 | 152/18805 | 0.065789474 |
| GO:0015813 | L-glutamate transmembrane transport | 6/122 | 34/18805 | 0.176470588 |
| GO:0035633 | maintenance of blood-brain barrier | 6/122 | 39/18805 | 0.153846154 |
| GO:0051781 | positive regulation of cell division | 8/122 | 99/18805 | 0.080808081 |
| GO:0071314 | cellular response to cocaine | 4/122 | 10/18805 | 0.4 |
| GO:0071526 | semaphorin-plexin signaling pathway | 6/122 | 48/18805 | 0.125 |
| GO:0031223 | auditory behavior | 4/122 | 12/18805 | 0.333333333 |
| GO:0042491 | inner ear auditory receptor cell differentiation | 6/122 | 50/18805 | 0.12 |
| GO:0050731 | positive regulation of peptidyl-tyrosine phosphorylation | 8/122 | 116/18805 | 0.068965517 |
| GO:0048864 | stem cell development | 7/122 | 87/18805 | 0.08045977 |
| GO:0030900 | forebrain development | 13/122 | 413/18805 | 0.031476998 |
| GO:0061387 | regulation of extent of cell growth | 7/122 | 99/18805 | 0.070707071 |
| GO:0061138 | morphogenesis of a branching epithelium | 9/122 | 191/18805 | 0.047120419 |
| GO:0071625 | vocalization behavior | 4/122 | 20/18805 | 0.2 |
| GO:0016049 | cell growth | 13/122 | 492/18805 | 0.026422764 |

Biological processes represented by outgoing ligands for pathways associated with neuronal signaling

| | | | | |
|---|---|---|---|---|
| GO:0040013 | negative regulation of locomotion | 12/122 | 421/18805 | 0.028503563 |
| GO:0048678 | response to axon injury | 6/122 | 87/18805 | 0.068965517 |
| GO:0022010 | central nervous system myelination | 4/122 | 27/18805 | 0.148148148 |
| GO:0032291 | axon ensheathment in central nervous system | 4/122 | 27/18805 | 0.148148148 |
| GO:0015807 | L-amino acid transport | 6/122 | 95/18805 | 0.063157895 |
| GO:0043113 | receptor clustering | 5/122 | 61/18805 | 0.081967213 |
| GO:0031128 | developmental induction | 4/122 | 33/18805 | 0.121212121 |
| GO:0006836 | neurotransmitter transport | 8/122 | 211/18805 | 0.037914692 |
| GO:2000352 | negative regulation of endothelial cell apoptotic process | 4/122 | 36/18805 | 0.111111111 |
| GO:0050679 | positive regulation of epithelial cell proliferation | 8/122 | 218/18805 | 0.036697248 |
| GO:0071711 | basement membrane organization | 4/122 | 38/18805 | 0.105263158 |
| GO:0031589 | cell-substrate adhesion | 10/122 | 361/18805 | 0.027700831 |
| GO:0043524 | negative regulation of neuron apoptotic process | 7/122 | 171/18805 | 0.040935673 |
| GO:0061101 | neuroendocrine cell differentiation | 3/122 | 18/18805 | 0.166666667 |
| GO:0001504 | neurotransmitter uptake | 4/122 | 46/18805 | 0.086956522 |
| GO:0014855 | striated muscle cell proliferation | 5/122 | 85/18805 | 0.058823529 |
| GO:0048771 | tissue remodeling | 7/122 | 192/18805 | 0.036458333 |
| GO:0055062 | phosphate ion homeostasis | 3/122 | 20/18805 | 0.15 |
| GO:0051347 | positive regulation of transferase activity | 8/122 | 263/18805 | 0.030418251 |
| GO:0001101 | response to acid chemical | 6/122 | 146/18805 | 0.04109589 |
| GO:0035176 | social behavior | 4/122 | 55/18805 | 0.072727273 |
| GO:0030539 | male genitalia development | 3/122 | 24/18805 | 0.125 |
| GO:0061756 | leukocyte adhesion to vascular endothelial cell | 4/122 | 58/18805 | 0.068965517 |
| GO:0032288 | myelin assembly | 3/122 | 25/18805 | 0.12 |
| GO:0007612 | learning | 6/122 | 160/18805 | 0.0375 |
| GO:0007631 | feeding behavior | 5/122 | 108/18805 | 0.046296296 |
| GO:0002092 | positive regulation of receptor internalization | 3/122 | 29/18805 | 0.103448276 |
| GO:0007162 | negative regulation of cell adhesion | 8/122 | 312/18805 | 0.025641026 |
| GO:0007596 | blood coagulation | 7/122 | 241/18805 | 0.029045643 |
| GO:0050806 | positive regulation of synaptic transmission | 6/122 | 177/18805 | 0.033898305 |
| GO:0050817 | coagulation | 7/122 | 246/18805 | 0.028455285 |
| GO:1902414 | protein localization to cell junction | 5/122 | 121/18805 | 0.041322314 |
| GO:0031644 | regulation of nervous system process | 5/122 | 124/18805 | 0.040322581 |
| GO:0042698 | ovulation cycle | 4/122 | 75/18805 | 0.053333333 |

Biological processes represented by outgoing ligands for pathways associated with neuronal signaling

| | | | | |
|---|---|---|---|---|
| GO:0050818 | regulation of coagulation | 4/122 | 76/18805 | 0.052631579 |
| GO:0045161 | neuronal ion channel clustering | 2/122 | 12/18805 | 0.166666667 |
| GO:0006068 | ethanol catabolic process | 2/122 | 14/18805 | 0.142857143 |
| GO:0043650 | dicarboxylic acid biosynthetic process | 2/122 | 14/18805 | 0.142857143 |
| GO:0061000 | negative regulation of dendritic spine development | 2/122 | 14/18805 | 0.142857143 |
| GO:0046541 | saliva secretion | 2/122 | 15/18805 | 0.133333333 |
| GO:0070207 | protein homotrimerization | 2/122 | 15/18805 | 0.133333333 |
| GO:0099550 | trans-synaptic signaling, modulating synaptic transmission | 2/122 | 15/18805 | 0.133333333 |
| GO:0043114 | regulation of vascular permeability | 3/122 | 50/18805 | 0.06 |
| GO:1903035 | negative regulation of response to wounding | 4/122 | 101/18805 | 0.03960396 |
| GO:0006750 | glutathione biosynthetic process | 2/122 | 16/18805 | 0.125 |
| GO:0009084 | glutamine family amino acid biosynthetic process | 2/122 | 16/18805 | 0.125 |
| GO:0023061 | signal release | 9/122 | 497/18805 | 0.018108652 |
| GO:0050427 | 3'-phosphoadenosine 5'-phosphosulfate metabolic process | 2/122 | 17/18805 | 0.117647059 |
| GO:0006584 | catecholamine metabolic process | 3/122 | 58/18805 | 0.051724138 |
| GO:0007625 | grooming behavior | 2/122 | 19/18805 | 0.105263158 |
| GO:0043031 | negative regulation of macrophage activation | 2/122 | 19/18805 | 0.105263158 |
| GO:0051923 | sulfation | 2/122 | 20/18805 | 0.1 |
| GO:0051345 | positive regulation of hydrolase activity | 5/122 | 188/18805 | 0.026595745 |
| GO:0060004 | reflex | 2/122 | 22/18805 | 0.090909091 |
| GO:0048857 | neural nucleus development | 3/122 | 69/18805 | 0.043478261 |
| GO:0098743 | cell aggregation | 2/122 | 24/18805 | 0.083333333 |

Biological processes represented by outgoing ligands for pathways associated with neuronal signaling

| FoldEnrichment | zScore | pvalue | p.adjust | qvalue |
| --- | --- | --- | --- | --- |
| 22.57040398 | 29.38596222 | 1.08E-44 | 2.47E-41 | 1.76E-41 |
| 10.74609807 | 17.08237122 | 2.90E-24 | 3.30E-21 | 2.35E-21 |
| 21.69368549 | 19.499088 | 2.20E-20 | 7.16E-18 | 5.10E-18 |
| 12.00462183 | 16.06983393 | 3.74E-20 | 1.06E-17 | 7.58E-18 |
| 18.24134252 | 18.19364895 | 7.20E-20 | 1.64E-17 | 1.17E-17 |
| 9.506391276 | 14.8260392 | 8.44E-20 | 1.75E-17 | 1.25E-17 |
| 6.976134115 | 10.53293853 | 2.27E-12 | 2.72E-10 | 1.94E-10 |
| 6.284651376 | 9.334761047 | 1.67E-10 | 1.65E-08 | 1.18E-08 |
| 9.067020251 | 10.12074509 | 4.70E-10 | 4.12E-08 | 2.94E-08 |
| 6.599237981 | 8.253859104 | 2.76E-08 | 1.62E-06 | 1.15E-06 |
| 10.14074633 | 9.143465603 | 5.62E-08 | 3.12E-06 | 2.22E-06 |
| 27.20106075 | 12.35652515 | 7.64E-08 | 4.05E-06 | 2.88E-06 |
| 23.71374527 | 11.47405502 | 1.80E-07 | 8.94E-06 | 6.37E-06 |
| 12.45570459 | 9.234867481 | 2.60E-07 | 1.26E-05 | 8.99E-06 |
| 61.6557377 | 15.50359639 | 3.44E-07 | 1.57E-05 | 1.12E-05 |
| 19.26741803 | 10.23994977 | 6.47E-07 | 2.59E-05 | 1.84E-05 |
| 51.37978142 | 14.1068671 | 8.02E-07 | 3.15E-05 | 2.24E-05 |
| 18.49672131 | 10.01070981 | 8.29E-07 | 3.20E-05 | 2.28E-05 |
| 10.6302996 | 8.407318314 | 8.82E-07 | 3.35E-05 | 2.39E-05 |
| 12.40201621 | 8.61377034 | 1.55E-06 | 5.34E-05 | 3.80E-05 |
| 4.851843766 | 6.396036595 | 2.88E-06 | 8.54E-05 | 6.08E-05 |
| 10.89874151 | 7.979741919 | 3.70E-06 | 0.000103882 | 7.40E-05 |
| 7.263110463 | 7.030215373 | 4.33E-06 | 0.000109615 | 7.81E-05 |
| 30.82786885 | 10.78483122 | 7.54E-06 | 0.0001718 | 0.00012236 |
| 4.072787552 | 5.58106484 | 1.88E-05 | 0.000348454 | 0.000248177 |

| | | | | |
| --- | --- | --- | --- | --- |
| 4.393520502 | 5.69053697 | 1.91E-05 | 0.000348454 | 0.000248177 |
| 10.6302996 | 7.275308823 | 2.17E-05 | 0.000385846 | 0.000274809 |
| 22.83545841 | 9.174898285 | 2.64E-05 | 0.000448382 | 0.000319348 |
| 22.83545841 | 9.174898285 | 2.64E-05 | 0.000448382 | 0.000319348 |
| 9.73511648 | 6.897240015 | 3.58E-05 | 0.000569864 | 0.00040587 |
| 12.63437248 | 7.354590108 | 4.71E-05 | 0.000701522 | 0.000499641 |
| 18.68355688 | 8.215860385 | 5.96E-05 | 0.000833997 | 0.000593992 |
| 5.844145754 | 5.718126331 | 7.09E-05 | 0.000955441 | 0.000680488 |
| 17.12659381 | 7.826274207 | 8.46E-05 | 0.001076938 | 0.000767021 |
| 5.656489698 | 5.58809748 | 8.90E-05 | 0.001114905 | 0.000794062 |
| 16.22519413 | 7.591698289 | 0.000104941 | 0.001258736 | 0.000896502 |
| 4.26978793 | 5.069059164 | 0.000123121 | 0.001424329 | 0.001014441 |
| 6.309797718 | 5.636437762 | 0.000126639 | 0.001457628 | 0.001038158 |
| 25.68989071 | 8.468537834 | 0.000202456 | 0.002207637 | 0.001572332 |
| 13.40342124 | 6.80608388 | 0.000222896 | 0.002362703 | 0.001682773 |
| 9.067020251 | 6.023534713 | 0.000229421 | 0.002420609 | 0.001724015 |
| 5.619663593 | 5.199175847 | 0.000258304 | 0.002675798 | 0.001905767 |
| 23.12090164 | 7.998231175 | 0.000280175 | 0.00285053 | 0.002030215 |
| 4.688649255 | 4.867978783 | 0.000320908 | 0.003154976 | 0.002247049 |
| 6.3344936 | 5.228861922 | 0.000381413 | 0.003606803 | 0.00256885 |
| 11.21013413 | 6.127649076 | 0.000445378 | 0.004159904 | 0.002962782 |
| 19.26741803 | 7.236110022 | 0.000488104 | 0.004514573 | 0.003215386 |
| 10.6302996 | 5.935668461 | 0.000545818 | 0.004868614 | 0.003467542 |
| 18.49672131 | 7.073927663 | 0.000552046 | 0.004876405 | 0.003473091 |
| 5.78022541 | 4.906919161 | 0.000619595 | 0.00536176 | 0.003818773 |
| 7.136080753 | 5.167716851 | 0.000692609 | 0.00584613 | 0.004163752 |
| 15.94544941 | 6.5086088 | 0.000860606 | 0.007029829 | 0.005006811 |
| 3.952290879 | 4.24927156 | 0.000984762 | 0.007874642 | 0.005608507 |
| 4.477076389 | 4.390042282 | 0.000999901 | 0.007939979 | 0.005655042 |
| 5.225062517 | 4.56371366 | 0.001048464 | 0.008245607 | 0.005872717 |
| 4.386078902 | 4.319854021 | 0.001126292 | 0.008790479 | 0.006260788 |
| 6.369394391 | 4.7881174 | 0.001155426 | 0.008956519 | 0.006379046 |
| 6.21529614 | 4.70837978 | 0.001288637 | 0.009789347 | 0.006972205 |
| 8.220765027 | 5.063218686 | 0.001436752 | 0.010770915 | 0.007671301 |

| | | | | |
| --- | --- | --- | --- | --- |
| 8.112597066 | 5.02064411 | 0.001509052 | 0.011166004 | 0.007952693 |
| 25.68989071 | 6.913428305 | 0.002640522 | 0.017047452 | 0.0121416 |
| 22.01990632 | 6.357722638 | 0.003609967 | 0.021938975 | 0.015625459 |
| 22.01990632 | 6.357722638 | 0.003609967 | 0.021938975 | 0.015625459 |
| 22.01990632 | 6.357722638 | 0.003609967 | 0.021938975 | 0.015625459 |
| 20.55191257 | 6.121434624 | 0.004147731 | 0.024237636 | 0.01726262 |
| 20.55191257 | 6.121434624 | 0.004147731 | 0.024237636 | 0.01726262 |
| 20.55191257 | 6.121434624 | 0.004147731 | 0.024237636 | 0.01726262 |
| 9.248360656 | 4.719281025 | 0.004181574 | 0.024372907 | 0.017358963 |
| 6.104528486 | 4.156528871 | 0.004242507 | 0.024472826 | 0.017430128 |
| 19.26741803 | 5.907001146 | 0.004720226 | 0.026627215 | 0.018964535 |
| 19.26741803 | 5.907001146 | 0.004720226 | 0.026627215 | 0.018964535 |
| 2.791255731 | 3.270371317 | 0.00511764 | 0.028656271 | 0.020409676 |
| 18.1340405 | 5.711178102 | 0.005326987 | 0.029183184 | 0.020784956 |
| 7.972724703 | 4.297662981 | 0.006340606 | 0.032916265 | 0.023443745 |
| 16.22519413 | 5.365426008 | 0.006641469 | 0.033785506 | 0.02406284 |
| 16.22519413 | 5.365426008 | 0.006641469 | 0.033785506 | 0.02406284 |
| 15.41393443 | 5.211631133 | 0.007348279 | 0.036170038 | 0.02576116 |
| 4.099450645 | 3.451362135 | 0.007656614 | 0.037525639 | 0.026726651 |
| 14.01266766 | 4.934883778 | 0.008858799 | 0.042593257 | 0.030335928 |
| 6.70171062 | 3.834184506 | 0.010226683 | 0.04766178 | 0.033945851 |
| 12.84494536 | 4.692032976 | 0.010495583 | 0.048052649 | 0.034224237 |

Biological processes represented by outgoing ligands for pathways associated with neuronal signaling

| geneID |
| --- |
| FLRT3/TENM4/TENM3/NRXN1/CBLN1/CADM3/CDH5/CNTN2/EFNA5/ESAM/L1CAM/MAG/MPZ/LRRC4C/LRRC4/LRRC4B/PECAM1/SELE/SELP/SELL/PCDHA11/PCDHA8/PCDHGA1/PCDHGA10/PCDHGA12/PCDHGA2/PCDHGA3/PCDHGA5/PCDHGA6/PCDHGA7/CDH20/PCDHGB5/PCDHGB6/PCDHGC5/LRFN4/LRFN |
| FLRT3/NRXN1/FGF8/CNTN2/CNTN1/EFNA1/EFNA2/EFNA4/EFNA5/L1CAM/MAG/NCAM1/LRRC4C/NRXN3/SEMA5A/SEMA5B/SEMA6D/SEMA6A/SEMA6B/LAMA2/FLRT2/UNC5A/PTPRS/SLITRK1/SLITRK2/SLITRK3/SLITRK4/SLITRK5/SLITRK6/SLIT1/SLIT2/NFASC |
| FLRT1/FLRT3/NRXN1/FGF1/FGF2/FGF6/FGF7/FGF3/FGF10/FGF8/FGF17/FGF18/FGF9/FGF20/FGF16/FGF21/FGF23/APLN/FLRT2 |
| FLRT1/FLRT3/SLC17A6/SLC17A8/NRXN1/CBLN1/FGF7/AGRN/EFNA1/EFNA5/NEGR1/LRRC4B/NRXN2/PRNP/FLRT2/LRFN4/LRFN5/PTPRS/SLITRK1/SLITRK2/SLITRK3/SLITRK4/SLITRK5/SLITRK6/SLIT1 |
| FLRT1/FLRT3/NRXN1/CBLN1/AGRN/EFNA5/NEGR1/LRRC4B/NRXN2/FLRT2/LRFN4/LRFN5/PTPRS/SLITRK1/SLITRK2/SLITRK3/SLITRK4/SLITRK5/SLITRK6/SLIT1 |
| FLRT1/FLRT3/TENM4/NRXN1/CBLN1/FGF2/PTN/AGRN/EFNA5/L1CAM/MAG/LRRC4B/DLL1/DLL3/DLL4/SEMA5A/SEMA6D/TGM2/FLRT2/PTPRS/SLITRK1/SLITRK2/SLITRK3/SLITRK4/SLITRK5/SLITRK6/SLIT1/SLIT2 |
| NRXN1/FGF1/FGF2/FGF6/FGF7/FGF3/FGF10/FGF8/FGF17/FGF18/FGF9/FGF20/FGF16/FGF21/FGF23/ANGPT1/GDF15/MIF/ADCYAP1/EFNA1/TENM1 |
| FLRT3/FGF1/FGF2/FGF7/FGF10/FGF8/FGF18/FGF16/ANGPT1/ANGPT2/MIF/PTN/EFNA5/L1CAM/SEMA5A/SEMA5B/FLRT2/SLIT1/SLIT2 |
| FLRT1/FLRT3/FGF1/FGF10/EFNA5/L1CAM/MAG/SEMA5A/SEMA5B/SEMA6D/PTPRS/SLITRK1/SLIT1/SLIT2 |
| FGF2/FGF8/FGF9/FGF20/GDF15/AGRN/EFNA5/L1CAM/MAG/DLL1/SEMA5A/SEMA6D/PTPRS/SLIT1 |
| SLC1A1/SLC1A2/NRXN1/FGF2/CNTN2/NRXN2/NRXN3/SLITRK1/SLITRK5/SLITRK6 |
| SLC17A6/SLC17A8/SLC1A1/SLC1A2/SLC1A3/SLC1A7 |
| SLC1A1/ANGPT1/CDH5/ESAM/PECAM1/LAMA2 |
| FGF1/FGF2/FGF6/FGF7/FGF3/FGF8/FGF9/PTN |
| SLC1A1/SLC1A2/SLC1A3/TGM2 |
| NCAM1/SEMA5A/SEMA5B/SEMA6D/SEMA6A/SEMA6B |
| SLC1A3/NRXN1/NRXN2/SLITRK6 |
| FGF2/FGF20/DLL1/JAG1/JAG2/SLITRK6 |
| FGF7/FGF10/FGF8/ANGPT1/EFNA1/EFNA5/PECAM1/PRNP |
| FGF2/JAG1/SEMA5A/SEMA5B/SEMA6D/SEMA6A/SEMA6B |
| SLC1A2/FGF2/FGF10/FGF8/CNTN2/EFNA2/SEMA5A/SEMA6B/COL3A1/PTPRS/SLITRK5/SLIT1/SLIT2 |
| EFNA5/L1CAM/MAG/SEMA5A/SEMA6D/PTPRS/SLIT1 |
| FGF1/FGF2/FGF7/FGF10/FGF8/DLL4/TGM2/COL4A1/SLIT2 |
| NRXN1/NRXN2/NRXN3/SLITRK1 |
| FLRT1/FLRT3/EFNA5/L1CAM/MAG/SEMA5A/SEMA5B/SEMA6D/PTPRS/SLITRK1/SLIT1/SLIT2/GDF9 |

Biological processes represented by outgoing ligands for pathways associated with neuronal signaling

| |
|---|
| FGF2/ANGPT2/GDF15/MIF/DLL4/JAG1/SEMA5A/SEMA6D/COL3A1/CD200/SLIT1/SLIT2 |
| FLRT3/SLC1A1/FGF2/PTN/MAG/PTPRS |
| TENM4/CNTN2/CNTN1/MAG |
| TENM4/CNTN2/CNTN1/MAG |
| SLC17A6/SLC17A8/SLC1A1/SLC1A2/SLC1A3/SLC1A7 |
| NRXN1/PTN/AGRN/NRXN2/SLITRK3 |
| FGF1/FGF2/FGF10/FGF8 |
| SLC17A6/SLC17A8/SLC1A1/SLC1A2/SLC1A3/SLC1A7/NRXN1/NRXN2 |
| FGF21/ANGPT1/CDH5/SEMA5A |
| FGF1/FGF2/FGF7/FGF10/FGF9/APLN/PTN/SEMA5A |
| COL3A1/COL4A1/LAMA2/FLRT2 |
| HSD17B12/ANGPT1/ANGPT2/CD34/EFNA1/EFNA5/L1CAM/JAG1/COL3A1/VWF |
| SLC1A1/FGF2/FGF8/FGF20/ANGPT1/MAG/PCDHGC5 |
| FGF2/FGF8/JAG1 |
| SLC17A8/SLC1A2/SLC1A3/SLC1A7 |
| TENM4/FGF2/FGF9/FGF20/ANGPT1 |
| UBASH3B/FGF10/FGF8/PTN/EFNA2/DLL4/JAG1 |
| SLC17A6/SLC17A8/FGF23 |
| FGF1/FGF2/FGF18/ANGPT1/ADCYAP1/EFNA1/TENM1/CD200 |
| SLC1A2/FGF21/COL3A1/COL4A1/COL4A6/GDF10 |
| NRXN1/NEGR1/NRXN2/NRXN3 |
| HSD17B3/FGF10/FGF8 |
| SELE/SELP/SELL/GP1BA |
| TENM4/CNTN1/MAG |
| SLC1A1/NRXN1/PTN/CNTN2/NRXN2/NRXN3 |
| GLS/GDF15/APLN/CNTN2/NEGR1 |
| ANGPT1/APLN/SELE |
| UBASH3B/ANGPT1/ANGPT2/EFNA5/JAG1/SEMA5A/SEMA6A/PRNP |
| UBASH3B/ANGPT1/ANGPT2/SELP/COL3A1/VWF/GP1BA |
| SLC1A1/SLC1A3/NRXN1/PTN/LAMA2/PRNP |
| UBASH3B/ANGPT1/ANGPT2/SELP/COL3A1/VWF/GP1BA |
| NRXN1/CDH5/NRXN2/PECAM1/SLITRK3 |
| TENM4/NRXN1/CBLN1/TAC1/MAG |
| PTN/SLIT2/GDF9/GDF10 |

Biological processes represented by outgoing ligands for pathways associated with neuronal signaling

| |
| --- |
| UBASH3B/ANGPT1/ANGPT2/GP1BA |
| AGRN/CNTN2 |
| SULT2A1/SULT1A1 |
| GLS/GLS2 |
| EFNA1/PTPRS |
| FGF10/NEGR1 |
| SLC1A2/MIF |
| CBLN1/SLITRK5 |
| ANGPT1/CDH5/SLIT2 |
| UBASH3B/FGF2/PTPRS/GP1BA |
| SLC1A1/SLC1A2 |
| GLS/GLS2 |
| NRXN1/FGF20/FGF23/MIF/ADCYAP1/EFNA5/NRXN2/TGM2/GDF9 |
| SULT2A1/SULT1A1 |
| SULT1A1/SLC1A1/SLITRK1 |
| SLC1A1/SLITRK5 |
| LRFN5/CD200 |
| SULT2A1/SULT1A1 |
| ADCYAP1/AGRN/EFNA1/TGM2/CD200 |
| SLC1A1/SLITRK6 |
| FGF2/FGF9/MAG |
| FGF6/MPZ |

Biological processes represented by outgoing ligands for pathways associated with neuronal signaling

| Count |
| --- |
| 41 |
| 32 |
| 19 |
| 25 |
| 20 |
| 28 |
| 21 |
| 19 |
| 14 |
| 14 |
| 10 |
| 6 |
| 6 |
| 8 |
| 4 |
| 6 |
| 4 |
| 6 |
| 8 |
| 7 |
| 13 |
| 7 |
| 9 |
| 4 |
| 13 |

Biological processes represented by outgoing ligands for pathways associated with neuronal signaling

| |
| --- |
| 12 |
| 6 |
| 4 |
| 4 |
| 6 |
| 5 |
| 4 |
| 8 |
| 4 |
| 8 |
| 4 |
| 10 |
| 7 |
| 3 |
| 4 |
| 5 |
| 7 |
| 3 |
| 8 |
| 6 |
| 4 |
| 3 |
| 4 |
| 3 |
| 6 |
| 5 |
| 3 |
| 8 |
| 7 |
| 6 |
| 7 |
| 5 |
| 5 |
| 4 |

Biological processes represented by outgoing ligands for pathways associated with neuronal signaling

| |
|---|
| 4 |
| 2 |
| 2 |
| 2 |
| 2 |
| 2 |
| 2 |
| 2 |
| 3 |
| 4 |
| 2 |
| 2 |
| 9 |
| 2 |
| 3 |
| 2 |
| 2 |
| 2 |
| 5 |
| 2 |
| 3 |
| 2 |
