## Supplementary material for "Ligand-receptor analysis reveals putative nerve-derived signals supporting axolotl limb regeneration": Table S3

| geneID | Annotation |
| --- | --- |
| AMEX60DD034416 | SGK1 |
| AMEX60DDU001003554 | ATF3 |
| AMEX60DD029882 | MMP19 |
| AMEX60DD020983 | LOC115462382[nr]\|LRRN1[hs] |
| AMEX60DD050490 | ANGPTL2 |
| AMEX60DD003447 | AMEX60DD003447 |
| AMEX60DD052157 | PLAU |
| AMEX60DD051558 | UTS2[nr] |
| AMEX60DD035775 | JAG1 |
| AMEX60DD031441 | SOCS3 |
| AMEX60DD032735 | STMN4 |
| AMEX60DD032737 | AMEX60DD032737 |
| AMEX60DD052557 | ANKRD1 |
| AMEX60DD040046 | MMP16 |
| AMEX60DD042971 | GADD45G[nr] |
| AMEX60DD044451 | ABCA1 |
| AMEX60DD010308 | LOC115074161[nr]\|TCAP[hs] |
| AMEX60DD049715 | PAK1 |
| AMEX60DD015376 | AMEX60DD015376 |
| AMEX60DD051918 | LOC112996718[nr]\|NDNF[hs] |
| AMEX60DD047252 | RCAN1 |
| AMEX60DD033369 | ALKAL2 |
| AMEX60DD041872 | RAI14 |
| AMEX60DD028507 | SDC4 |
| AMEX60DD005835 | LOC103187479[nr] |
| AMEX60DD021911 | LOC104378139[nr]\|GSDME[hs] |
| AMEX60DD003448 | ANKDD1A |
| AMEX60DD044984 | SMAD1 |
| AMEX60DD040045 | AMEX60DD040045 |
| AMEX60DD052283 | ADAM8 |
| AMEX60DD017278 | LOC115466568[nr]\|SOCS3[hs] |
| AMEX60DD038078 | AMEX60DD038078 |
| AMEX60DD016860 | ADAMTS4[nr] |
| AMEX60DD044555 | SETD7 |
| AMEX60DD011379 | LGMN |
| AMEX60DD047580 | CCDC80 |
| AMEX60DD021720 | KLF6 |
| AMEX60DD008952 | CAMK1G.L[nr]\|CAMK1G[hs] |
| AMEX60DD008633 | LYPA_23C008224[nr]\|ARL8A[hs] |
| AMEX60DD025318 | LOC102367007[nr]\|DUSP10[hs] |
| AMEX60DD002049 | PCOLCE2.L[nr]\|PCOLCE2[hs] |
| AMEX60DD024643 | LOC102356564[nr]\|CDC42EP2[hs] |
| AMEX60DD005014 | CSRP3 |
| AMEX60DD038229 | GRB10 |

| | |
| --- | --- |
| AMEX60DD000845 | SEZ6L |
| AMEX60DD022074 | LOC102368179[nr]\|IGF2BP3[hs] |
| AMEX60DD051015 | TOR4A |
| AMEX60DD035181 | EZR[nr] |
| AMEX60DD005834 | LLAP_5861[nr]\|FHL3[hs] |
| AMEX60DD044914 | NDNF |
| AMEX60DD042644 | RGMB |
| AMEX60DD034086 | ATG5[nr] |
| AMEX60DD031723 | DDX39A |
| AMEX60DD003784 | LRRC49 |
| AMEX60DD048243 | SH3KBP1 |
| AMEX60DD006471 | KIAA0930 |
| AMEX60DD055215 | NABP1 |
| AMEX60DD031925 | JUNB |
| AMEX60DD020638 | ZFAND2A[nr]\|ZFAND2B[hs] |
| AMEX60DD038877 | EOD39_8878[nr]\|TUBB6[hs] |
| AMEX60DD050581 | LOC115096830[nr] |
| AMEX60DD042146 | IL6ST[hs] |
| AMEX60DD014638 | LOC102946965[nr]\|SAFB[hs] |
| AMEX60DD022427 | ETV1 |
| AMEX60DD008837 | NRAS |
| AMEX60DD007117 | MAS1[hs] |
| AMEX60DD037513 | IL13RA1 |
| AMEX60DD049591 | FAT3 |
| AMEX60DD047489 | ROBO1 |
| AMEX60DD042612 | ELL2 |
| AMEX60DD034502 | FAM89A |
| AMEX60DD036324 | FOSL2 |
| AMEX60DD003207 | OSTN |
| AMEX60DD029567 | LOC115469481[nr]\|MYG1[hs] |
| AMEX60DD036066 | E1301_TTI023775[nr]\|LOC100130764[hs] |
| AMEX60DD018826 | LOC114598699[nr]\|AKR1A1[hs] |
| AMEX60DD014678 | HNRNPM |
| AMEX60DD013457 | GADD45B |
| AMEX60DD043378 | PLIN2 |
| AMEX60DD030480 | SHISA8[nr]\|SHISA9[hs] |
| AMEX60DD037539 | PLS3 |
| AMEX60DD015377 | AMEX60DD015377 |
| AMEX60DD042525 | RASA1 |
| AMEX60DD038835 | AMEX60DD038835 |
| AMEX60DD015173 | N/A |
| AMEX60DD043166 | ABHD17B |
| AMEX60DD040043 | LOC104377790[nr]\|MMP16[hs] |
| AMEX60DD013558 | SBNO2 |
| AMEX60DD002730 | LOC115479205[nr]\|DBNDD2[hs] |

| | |
| --- | --- |
| AMEX60DD051119 | AMEX60DD051119 |
| AMEX60DD045046 | SH3D19 |
| AMEX60DD011093 | TNFAIP2 |
| AMEX60DD037111 | DCX |
| AMEX60DD055845 | RPRM |
| AMEX60DD054655 | AMEX60DD054655 |
| AMEX60DD001612 | PIK3CA[nr] |
| AMEX60DD007136 | CAPG[nr] |
| AMEX60DD053555 | DR999_PMT10980[nr]\|ADAMTS15[hs] |
| AMEX60DD007363 | SERPING1[nr] |
| AMEX60DD024177 | LOC115082093[nr]\|IFRD2[hs] |
| AMEX60DD033135 | KCNS3 |
| AMEX60DD041318 | LOC114069761[nr] |
| AMEX60DD022087 | GPNMB |
| AMEX60DD053008 | CALHM2 |
| AMEX60DD034565 | THBS2 |
| AMEX60DD021913 | GSDME |
| AMEX60DD017478 | LOC115080455[nr]\|ZNF34[hs] |
| AMEX60DD027407 | SALL4[nr] |
| AMEX60DD053593 | KCNJ5 |
| AMEX60DD052336 | FBLIM1 |
| AMEX60DD017900 | LOC115075999[nr]\|BTG3[hs] |
| AMEX60DD014261 | LOC115479890[nr]\|PLIN3[hs] |
| AMEX60DD042779 | TRIM36 |
| AMEX60DD036062 | AMEX60DD036062 |
| AMEX60DD025481 | PRICKLE3[nr]\|PRICKLE2[hs] |
| AMEX60DD019448 | JUN[nr] |
| AMEX60DD001158 | XBP1 |
| AMEX60DD039796 | CLVS1 |
| AMEX60DD038079 | SFRP4 |
| AMEX60DD006053 | PTP4A2[nr] |
| AMEX60DDU001004179 | FAM167A |
| AMEX60DDU001009929 | LOC106702273[nr]\|ENV[hs] |
| AMEX60DD008090 | AMEX60DD008090 |
| AMEX60DD028600 | PLCG1 |
| AMEX60DD030524 | SLURP1L.S[nr] |
| AMEX60DD051313 | TMEM52 |
| AMEX60DD050813 | LOC114668437[nr] |
| AMEX60DD055210 | MYO1B |
| AMEX60DDU001003562 | NEK2 |
| AMEX60DD056210 | AMEX60DD056210 |
| AMEX60DD038468 | SOX4 |
| AMEX60DD042966 | DIRAS2 |
| AMEX60DD036217 | LOC102930307[nr]\|ANKRD9[hs] |
| AMEX60DD055987 | GPR39 |

| | |
| --- | --- |
| AMEX60DD052475 | RHOBTB1 |
| AMEX60DD009336 | MMP14 |
| AMEX60DD049004 | ARL11 |
| AMEX60DD004415 | TALDO1 |
| AMEX60DD022073 | IGF2BP3 |
| AMEX60DD036064 | AMEX60DD036064 |
| AMEX60DD001667 | EIF4A2[nr] |
| AMEX60DDU001012375 | AMEX60DDU001012375 |
| AMEX60DD036072 | FLVCR1[hs] |
| AMEX60DD001697 | DLG1 |
| AMEX60DD015936 | LOC107100331[nr] |
| AMEX60DD007769 | PHLDA1 |
| AMEX60DD050363 | LOC108704699[nr]\|FLJ23816[hs] |
| AMEX60DD025091 | PPP1R14B |
| AMEX60DD053818 | AMEX60DD053818 |
| AMEX60DD006425 | FKBP4 |
| AMEX60DD043572 | RASGEF1B |
| AMEX60DDU001003556 | AMEX60DDU001003556 |
| AMEX60DD028832 | RNF14 |
| AMEX60DD043092 | SLC1A1 |
| AMEX60DD042956 | ROR2 |
| AMEX60DD015426 | PLA2G15[nr] |
| AMEX60DD019340 | PDE4B |
| AMEX60DD028302 | LOC107299019[nr]\|TNFRSF12A[hs] |
| AMEX60DD013400 | VGF[nr] |
| AMEX60DD017319 | LOC108794947[nr]\|KCNJ14[hs] |
| AMEX60DD011231 | ZC3H14 |
| AMEX60DD013538 | MIDN |
| AMEX60DD037682 | PCDH19 |
| AMEX60DD014613 | LOC115088447[nr]\|TCAF2[hs] |
| AMEX60DD039962 | PKIA |
| AMEX60DD036050 | SLC30A1 |
| AMEX60DD041349 | TMEM8B |
| AMEX60DD033320 | SOX11 |
| AMEX60DD038834 | BASP1 |
| AMEX60DD008341 | AMEX60DD008341 |
| AMEX60DD039263 | PTPRM |
| AMEX60DDU001005398 | LRIG3 |
| AMEX60DD025967 | RASD1[nr] |
| AMEX60DD016250 | LOC108697778[nr] |
| AMEX60DD015759 | TAGLN2[hs] |
| AMEX60DD019647 | TTC39A |
| AMEX60DD018686 | SOAT1.S[nr]\|SOAT1[hs] |
| AMEX60DD023135 | NS[nr]\|GNL3[hs] |
| AMEX60DD044982 | OTUD4 |

| | |
|---|---|
| AMEX60DD014836 | SYT11 |
| AMEX60DD037781 | RAB9B |
| AMEX60DDU001003557 | AMEX60DDU001003557 |
| AMEX60DD031772 | PGLS |
| AMEX60DD008326 | AMEX60DD008326 |
| AMEX60DDU001019230 | AMEX60DDU001019230 |
| AMEX60DD037112 | AMEX60DD037112 |
| AMEX60DD028948 | SAR1B |
| AMEX60DD029230 | ATF4 |
| AMEX60DDU001011113 | AMEX60DDU001011113 |
| AMEX60DD009491 | CARMIL3 |
| AMEX60DD037812 | PRRG3[nr] |
| AMEX60DD025352 | STX5 |
| AMEX60DD050602 | AMEX60DD050602 |
| AMEX60DD025924 | FAM83G[nr] |
| AMEX60DD004821 | GALNT18 |
| AMEX60DD007977 | LEP |
| AMEX60DD004316 | PARPI_0008216[nr]\|SYT12[hs] |
| AMEX60DD002444 | PIK3CB |
| AMEX60DD022646 | LOC115084458[nr]\|ENTPD3[hs] |
| AMEX60DD011531 | INAFM2 |
| AMEX60DD049269 | MTUS2 |
| AMEX60DD025933 | FLII |
| AMEX60DD047079 | LOC115076798[nr]\|NECTIN1[hs] |
| AMEX60DD042314 | LHFPL2 |
| AMEX60DD027071 | TPD52L2 |
| AMEX60DD020358 | METTL26 |
| AMEX60DD006291 | MDFIC |
| AMEX60DD053991 | LOC115481896[nr] |
| AMEX60DD029894 | ITGA7 |
| AMEX60DD051020 | RNF224 |
| AMEX60DD029163 | BTN3[nr]\|BTN1A1[hs] |
| AMEX60DD025819 | DV515_00007960[nr]\|GSPT1[hs] |
| AMEX60DD029626 | LOC114019771[nr] |
| AMEX60DD042813 | SEMA6A |
| AMEX60DD021937 | SNX10[nr] |
| AMEX60DD049777 | FAM168A |
| AMEX60DDU001001083 | AP3B2 |
| AMEX60DDU001001089 | AP3B2 |
| AMEX60DD054488 | AMEX60DD054488 |
| AMEX60DD006845 | TMTC1 |
| AMEX60DD037994 | PPP1R17 |
| AMEX60DD004685 | DR999_PMT08429[nr]\|TSG101[hs] |
| AMEX60DD025890 | NPTX2 |
| AMEX60DD028733 | STC2 |

| | |
| --- | --- |
| AMEX60DD003907 | CCDC33 |
| AMEX60DD001854 | TIPARP |
| AMEX60DDU001014083 | AMEX60DDU001014083 |
| AMEX60DD001286 | LOC115469253[nr]\|IL1B[hs] |
| AMEX60DD035815 | FLRT3 |
| AMEX60DD046377 | LOC102357479[nr]\|NEFL[hs] |
| AMEX60DD027344 | TFAP2C |
| AMEX60DD051917 | AMEX60DD051917 |
| AMEX60DDU001016538 | AMEX60DDU001016538 |
| AMEX60DD025845 | METTL9 |
| AMEX60DD030473 | SEPTIN3 |
| AMEX60DD044311 | HERC3[nr] |
| AMEX60DD042062 | ISL1 |
| AMEX60DD046795 | CBS |
| AMEX60DD027519 | LOC115476461[nr]\|RNF182[hs] |
| AMEX60DD038119 | HECW1 |
| AMEX60DD037632 | LOC112547415[nr] |
| AMEX60DD054436 | ACY3 |
| AMEX60DD000137 | LOC101939207[nr]\|SEPTIN2[hs] |
| AMEX60DD005746 | STMN1 |
| AMEX60DDU001038167 | ROHU_007131[nr] |
| AMEX60DD039549 | ZNF521 |
| AMEX60DD022403 | CACNB2 |
| AMEX60DD011612 | AMEX60DD011612 |
| AMEX60DD054152 | AMEX60DD054152 |
| AMEX60DD011149 | TMED10 |
| AMEX60DD045214 | AMEX60DD045214 |
| AMEX60DDU001020704 | AMEX60DDU001020704 |
| AMEX60DDU001023374 | AMEX60DDU001023374 |
| AMEX60DD036923 | MONAX_5E001642[nr] |
| AMEX60DD018519 | RGS2.L[nr]\|RGS2[hs] |
| AMEX60DD024563 | ITPKC |
| AMEX60DD005250 | MAPK8IP1 |
| AMEX60DD047042 | AMEX60DD047042 |
| AMEX60DD027684 | MMP9[nr]\|MMP2[hs] |
| AMEX60DD034168 | DR999_PMT02170[nr]\|DCBLD1[hs] |
| AMEX60DD021890 | AMEX60DD021890 |
| AMEX60DDU001017481 | DPX16_12726[nr] |
| AMEX60DD050919 | AMEX60DD050919 |
| AMEX60DD043441 | LOC112981655[nr] |
| AMEX60DD046012 | ZFYVE28 |
| AMEX60DD039651 | DTNA.L[nr]\|DTNA[hs] |
| AMEX60DDU001021465 | AMEX60DDU001021465 |
| AMEX60DD025162 | ZFPL1 |
| AMEX60DD021748 | CREM |

| | |
| --- | --- |
| AMEX60DD051976 | AMEX60DD051976 |
| AMEX60DD015935 | LOC107100331[nr] |
| AMEX60DD035554 | ATF1 |
| AMEX60DD027546 | LOC115098235[nr]\|TGM5[hs] |
| AMEX60DD055773 | GCA |
| AMEX60DD053557 | AMEX60DD053557 |
| AMEX60DD023374 | LOC108714668[nr]\|FGL2[hs] |
| AMEX60DDU001036353 | AMEX60DDU001036353 |
| AMEX60DD003720 | SCG3 |
| AMEX60DD040292 | RSPO2 |
| AMEX60DD025013 | LOC115096907[nr]\|BANF1[hs] |
| AMEX60DD032130 | ZSWIM4 |
| AMEX60DD006636 | BPGM |
| AMEX60DD028413 | LOC110078543[nr]\|PITPNA[hs] |
| AMEX60DDU001010287 | AMEX60DDU001010287 |
| AMEX60DD030120 | SMIM3[nr] |
| AMEX60DD054101 | SRSF1.L[nr]\|SRSF1[hs] |
| AMEX60DD007756 | EEF1A1[nr] |
| AMEX60DD052091 | WNT4 |
| AMEX60DD032730 | CHRNA2[hs] |
| AMEX60DD000588 | AMEX60DD000588 |
| AMEX60DD048452 | DMD[nr] |
| AMEX60DDU001028747 | AMEX60DDU001028747 |
| AMEX60DD000473 | PISD |
| AMEX60DD023357 | N/A |
| AMEX60DDU001040666 | AMEX60DDU001040666 |
| AMEX60DD049798 | AMEX60DD049798 |
| AMEX60DD048801 | AMEX60DD048801 |
| AMEX60DD002691 | ARHGEF4 |
| AMEX60DDU001030873 | AMEX60DDU001030873 |
| AMEX60DD006965 | CREBL2 |
| AMEX60DD024738 | AMEX60DD024738 |
| AMEX60DD041475 | LOC115092445[nr] |
| AMEX60DD009935 | TMEM92[nr] |
| AMEX60DDU001005706 | AMEX60DDU001005706 |
| AMEX60DD051546 | DR999_PMT02869[nr]\|SLC66A1[hs] |
| AMEX60DD021893 | KIAA1217 |
| AMEX60DD055947 | THSD7B[nr] |
| AMEX60DD000336 | MMP11 |
| AMEX60DD023385 | RUVBL1 |
| AMEX60DD008867 | MAGI3 |
| AMEX60DD025055 | SNX32 |
| AMEX60DD017365 | LOC107649667[nr]\|MIER2[hs] |
| AMEX60DD021647 | LOC108698892[nr] |
| AMEX60DDU001015497 | TOR4A |

| | |
| --- | --- |
| AMEX60DD016993 | AMEX60DD016993 |
| AMEX60DD025697 | TNRC18 |
| AMEX60DD016169 | FBL |
| AMEX60DDU001000110 | FAM98A |
| AMEX60DD001806 | KPNA4 |
| AMEX60DD009263 | AMEX60DD009263 |
| AMEX60DD031337 | AATK |
| AMEX60DD017969 | AMEX60DD017969 |
| AMEX60DD050830 | TMEM268 |
| AMEX60DDU001021326 | LOC102461666[nr] |
| AMEX60DD025554 | DUSP9[nr] |
| AMEX60DDU001010524 | AMEX60DDU001010524 |
| AMEX60DD029823 | KRT5[hs] |
| AMEX60DD019361 | JAK1 |
| AMEX60DD022358 | AMEX60DD022358 |
| AMEX60DD000585 | CDK2AP1 |
| AMEX60DDU001014353 | AMEX60DDU001014353 |
| AMEX60DD045112 | NPY2R |
| AMEX60DDU001002251 | AMEX60DDU001002251 |
| AMEX60DD010539 | AMEX60DD010539 |
| AMEX60DD043392 | SH3GL2 |
| AMEX60DD049099 | DNAJC15 |
| AMEX60DDU001010948 | AMEX60DDU001010948 |
| AMEX60DD051604 | CELA2A.L[nr]\|CELA2A[hs] |
| AMEX60DD024985 | LOC115096570[nr]\|RBM14[hs] |
| AMEX60DDU001033031 | AMEX60DDU001033031 |
| AMEX60DD025435 | G6PD |
| AMEX60DDU001038784 | ROHU_019343[nr] |
| AMEX60DD042075 | FST |
| AMEX60DD032728 | LOC115088192[nr] |
| AMEX60DD015221 | LOC115077183[nr]\|CCT3[hs] |
| AMEX60DD005928 | LOC101868296[nr] |
| AMEX60DD011331 | SLC25A29 |
| AMEX60DD025726 | ACTB.L[nr]\|ACTB[hs] |
| AMEX60DD049487 | LOC115469592[nr]\|MMP13[hs] |
| AMEX60DD041662 | SYT4 |
| AMEX60DDU001034629 | AMEX60DDU001034629 |
| AMEX60DD022499 | THSD7A[nr]\|KIAA0960[hs] |
| AMEX60DD054443 | HSPB1 |
| AMEX60DD005438 | NKAIN1 |
| AMEX60DD008618 | SYT2 |
| AMEX60DD052972 | TRIM8 |
| AMEX60DD005308 | MADD |
| AMEX60DD004518 | LSP1[nr] |
| AMEX60DD046517 | TTC31 |

| | |
|---|---|
| AMEX60DDU001004971 | HN1[nr]\|JPT1[hs] |
| AMEX60DD053558 | AMEX60DD053558 |
| AMEX60DDU001015571 | AMEX60DDU001015571 |
| AMEX60DDU001041923 | USP5 |
| AMEX60DD008903 | PPM1J[nr]\|PPM1H[hs] |
| AMEX60DD034828 | AMEX60DD034828 |
| AMEX60DD044445 | AMEX60DD044445 |
| AMEX60DD051294 | AMEX60DD051294 |
| AMEX60DD019640 | OSBPL9 |
| AMEX60DD032821 | FAM167A |
| AMEX60DD037327 | AMEX60DD037327 |
| AMEX60DD037332 | AMEX60DD037332 |
| AMEX60DD004343 | AMEX60DD004343 |
| AMEX60DD035743 | AMEX60DD035743 |
| AMEX60DD043586 | GSR[nr] |
| AMEX60DD016253 | LOC115080704[nr]\|KCNJ11[hs] |
| AMEX60DD035497 | PERP.S[nr]\|PERP[hs] |
| AMEX60DD043069 | DAPK1 |
| AMEX60DD048156 | LOC112102074[nr]\|ZMYM1[hs] |
| AMEX60DD056013 | DDX18 |
| AMEX60DD022160 | FAM171A1 |
| AMEX60DDU001014719 | AMEX60DDU001014719 |
| AMEX60DD030267 | N/A |
| AMEX60DD020640 | IL4R |
| AMEX60DD016852 | LOC115078503[nr]\|DNAJA1[hs] |
| AMEX60DDU001003558 | XELAEV_18029300MG[nr] |
| AMEX60DD039038 | SLC39A6 |
| AMEX60DD020860 | LOC114443000[nr] |
| AMEX60DDU001011938 | AMEX60DDU001011938 |
| AMEX60DDU001032895 | AMEX60DDU001032895 |
| AMEX60DD027617 | OSER1 |
| AMEX60DD019083 | AMEX60DD019083 |
| AMEX60DD034725 | NCOA7 |
| AMEX60DDU001007191 | AMEX60DDU001007191 |
| AMEX60DD040490 | C-MYC[nr]\|MYC[hs] |
| AMEX60DD041518 | N/A |
| AMEX60DD017037 | LOC115095096[nr]\|CDH1[hs] |
| AMEX60DD037033 | VRK3 |
| AMEX60DD038551 | CDH6 |
| AMEX60DD004103 | KLF13[nr] |
| AMEX60DD018132 | BCAM |
| AMEX60DDU001040363 | LOC108698892[nr]\|ERV3-2[hs] |
| AMEX60DD006741 | LOC104275510[nr]\|C2CD5[hs] |
| AMEX60DD037157 | GAB3 |
| AMEX60DD025648 | PIM2[nr]\|PIM3[hs] |

| | |
|---|---|
| AMEX60DD022857 | DR999_PMT13590[nr]\|SPRY3[hs] |
| AMEX60DDU001007086 | AMEX60DDU001007086 |
| AMEX60DD028555 | LOC115073331[nr]\|EDEM2[hs] |
| AMEX60DD036033 | LOC113105762[nr] |
| AMEX60DD020584 | BMERB1 |
| AMEX60DD033882 | KLHL32 |
| AMEX60DD053023 | STN1.S[nr]\|STN1[hs] |
| AMEX60DD042086 | SNX18 |
| AMEX60DD051785 | LOC115095651[nr]\|HK1[hs] |
| AMEX60DD036805 | ZGC:113208[nr] |
| AMEX60DD007292 | RHOD[nr]\|RHOF[hs] |
| AMEX60DD020597 | SYT17[nr] |
| AMEX60DD008142 | AMEX60DD008142 |
| AMEX60DD039193 | AMEX60DD039193 |
| AMEX60DD001614 | AMEX60DD001614 |
| AMEX60DD004259 | EIF3J |
| AMEX60DD025233 | FOSL1 |
| AMEX60DD037573 | GPR174 |
| AMEX60DD007713 | C1H12ORF29[nr]\|C12ORF29[hs] |
| AMEX60DD004131 | CLK3[hs] |
| AMEX60DDU001034996 | AMEX60DDU001034996 |
| AMEX60DDU001024810 | AMEX60DDU001024810 |
| AMEX60DDU001034330 | AMEX60DDU001034330 |
| AMEX60DD003986 | SCAMP2 |
| AMEX60DDU001035613 | LOC102747947[nr]\|PTPRM[hs] |
| AMEX60DD043215 | GOLM1 |
| AMEX60DD031854 | ANGPTL6[nr]\|ANGPTL2[hs] |
| AMEX60DD034076 | AMEX60DD034076 |
| AMEX60DD048303 | PLCXD2 |
| AMEX60DD037959 | ARPP21 |
| AMEX60DD012899 | LOC115457988[nr]\|ATP1B2[hs] |
| AMEX60DD022076 | IGF2BP3 |
| AMEX60DD050364 | N/A |
| AMEX60DD033123 | LOC115088060[nr]\|NT5C1A[hs] |
| AMEX60DD029283 | UY3_15867[nr]\|DDX17[hs] |
| AMEX60DD024672 | XELAEV_18000510MG[nr] |
| AMEX60DDU001001770 | AMEX60DDU001001770 |
| AMEX60DD022556 | LOC115094425[nr]\|DGKD[hs] |
| AMEX60DD029374 | EIF3L |
| AMEX60DD031113 | DR999_PMT13891[nr]\|KPNA2[hs] |
| AMEX60DD043189 | LOC115463407[nr]\|ANXA1[hs] |
| AMEX60DD025711 | OJAV_G00075610[nr]\|ACTG1[hs] |
| AMEX60DD033461 | LRRC1 |
| AMEX60DDU001000691 | LOC105357518[nr] |
| AMEX60DD010557 | LOC115085687[nr]\|TRIM11[hs] |

| | |
| --- | --- |
| AMEX60DDU001038146 | AMEX60DDU001038146 |
| AMEX60DD003890 | CD276 |
| AMEX60DD021508 | C14H16ORF72[nr]\|C16ORF72[hs] |
| AMEX60DD029451 | ENDOU |
| AMEX60DD033879 | AMEX60DD033879 |
| AMEX60DD024930 | RECK |
| AMEX60DD034407 | TCP1[nr] |
| AMEX60DD010842 | LOC114668437[nr] |
| AMEX60DD002187 | AP1S3[nr] |
| AMEX60DDU001033227 | AMEX60DDU001033227 |
| AMEX60DD023546 | N/A |
| AMEX60DD037634 | AMEX60DD037634 |
| AMEX60DD023988 | ATP2B2 |
| AMEX60DD056696 | AMEX60DD056696 |
| AMEX60DD029928 | PA2G4 |
| AMEX60DD055470 | AMEX60DD055470 |
| AMEX60DD026814 | AMEX60DD026814 |
| AMEX60DD003206 | AMEX60DD003206 |
| AMEX60DD027157 | UY3_09586[nr]\|TBC1D20[hs] |
| AMEX60DD021836 | BAMBI |
| AMEX60DD001816 | SCHIP1 |
| AMEX60DDU001018046 | AMEX60DDU001018046 |
| AMEX60DD029895 | AMEX60DD029895 |
| AMEX60DD008688 | CDKN1A |
| AMEX60DD029899 | AV530_011063[nr]\|CD63[hs] |
| AMEX60DD044444 | FSD1L |
| AMEX60DDU001028200 | AMEX60DDU001028200 |
| AMEX60DD026400 | N/A |
| AMEX60DD022030 | H355_002000[nr]\|TRAK1[hs] |
| AMEX60DD046684 | LOC115462128[nr]\|KAZALD1[hs] |
| AMEX60DDU001026773 | LOC109975224[nr] |
| AMEX60DDU001035077 | AMEX60DDU001035077 |
| AMEX60DD013994 | SUGP2 |
| AMEX60DD054271 | CLDN3 |
| AMEX60DD038356 | SMAX5B_007995[nr]\|TUBB2B[hs] |
| AMEX60DD014112 | JUND |
| AMEX60DD019201 | NTNG1 |
| AMEX60DD054426 | STYXL1.L[nr]\|STYXL1[hs] |
| AMEX60DD048272 | DCUN1D2 |
| AMEX60DD007226 | AMEX60DD007226 |
| AMEX60DD032909 | MMUT |
| AMEX60DDU001025828 | AMEX60DDU001025828 |
| AMEX60DD021298 | LOC104515353[nr]\|CRHR2[hs] |
| AMEX60DD051697 | AMEX60DD051697 |
| AMEX60DD009658 | LOC115160571[nr] |

| | |
|---|---|
| AMEX60DD040678 | N/A |
| AMEX60DD010423 | AMEX60DD010423 |
| AMEX60DD017621 | WDR88 |
| AMEX60DD002964 | LOC114092512[nr] |
| AMEX60DD003205 | AMEX60DD003205 |
| AMEX60DD055067 | KLF7 |
| AMEX60DD015393 | NRAD[nr]\|RRAD[hs] |
| AMEX60DD001802 | NMD3 |
| AMEX60DD003380 | LOC115460661[nr]\|CARTPT[hs] |
| AMEX60DDU001038869 | LOC108785838[nr] |
| AMEX60DD048652 | TMEM47 |
| AMEX60DD003706 | MAPK6 |
| AMEX60DD003450 | PLEKHO2 |
| AMEX60DD023770 | MAGI1 |
| AMEX60DD014607 | LOC102360278[nr]\|SLC12A2[hs] |
| AMEX60DD007575 | DR999_PMT05248[nr]\|PIM3[hs] |
| AMEX60DD000451 | AMEX60DD000451 |
| AMEX60DD029013 | HNRNPAB |
| AMEX60DD050852 | ARRDC1 |
| AMEX60DD014943 | TUFT1 |
| AMEX60DD043422 | TMEM215 |
| AMEX60DDU001004181 | AMEX60DDU001004181 |
| AMEX60DD047404 | ADAMTS5 |
| AMEX60DD021586 | DPP6 |
| AMEX60DDU001036190 | AMEX60DDU001036190 |
| AMEX60DD008920 | LOC104546936[nr]\|KCND3[hs] |
| AMEX60DD019096 | ZNF326 |
| AMEX60DD020092 | AMEX60DD020092 |
| AMEX60DD024893 | GPR4 |
| AMEX60DDU001033107 | AMEX60DDU001033107 |
| AMEX60DD003203 | AMEX60DD003203 |
| AMEX60DD021489 | GRIN2A |
| AMEX60DD012106 | GALNT16 |
| AMEX60DD046191 | PANK2[hs] |
| AMEX60DD025170 | LOC102941138[nr]\|PRPF39[hs] |
| AMEX60DD017254 | DUSP22A.L[nr]\|DUSP15[hs] |
| AMEX60DD028218 | LOC115094131[nr]\|TRIM69[hs] |
| AMEX60DDU001024631 | AMEX60DDU001024631 |
| AMEX60DD000742 | LOC104149398[nr]\|SSH1[hs] |
| AMEX60DDU001039974 | AMEX60DDU001039974 |
| AMEX60DD001056 | TBX3 |
| AMEX60DD041592 | UBAP2 |
| AMEX60DD034633 | IRF2BP2 |
| AMEX60DD037385 | RBMX[nr] |
| AMEX60DD005058 | CTTN |

| | |
| --- | --- |
| AMEX60DD027749 | PPARGC1B |
| AMEX60DD052701 | LOC115113674[nr] |
| AMEX60DD053080 | ADD3 |
| AMEX60DD032937 | LOC108785582[nr] |
| AMEX60DDU001001948 | AMEX60DDU001001948 |
| AMEX60DD018279 | LOC115100279[nr] |
| AMEX60DDU001018683 | AMEX60DDU001018683 |
| AMEX60DD032993 | AMEX60DD032993 |
| AMEX60DD001737 | PHC3 |
| AMEX60DD052854 | RRP12 |
| AMEX60DD019897 | AMEX60DD019897 |
| AMEX60DD006241 | SEMA3D.L[nr]\|SEMA3D[hs] |
| AMEX60DD007955 | FLNC |
| AMEX60DD023686 | WNK2[nr]\|WNK1[hs] |
| AMEX60DDU001011158 | DR999_PMT03948[nr]\|TENT5A[hs] |
| AMEX60DD048850 | DACH1 |
| AMEX60DD054474 | DR999_PMT03843[nr]\|RASA4[hs] |
| AMEX60DD014074 | ARRDC2 |
| AMEX60DD028206 | LOC115094691[nr]\|PRSS27[hs] |
| AMEX60DD048278 | LAMP1 |
| AMEX60DDU001012648 | AMEX60DDU001012648 |
| AMEX60DD011173 | WDR3[nr] |
| AMEX60DD010444 | LOC115082302[nr]\|TRIM7[hs] |
| AMEX60DD034524 | PGBD5 |
| AMEX60DD028892 | IRF1 |
| AMEX60DDU001016885 | AMEX60DDU001016885 |
| AMEX60DD008812 | PIM1 |
| AMEX60DD021417 | PRKAG2 |
| AMEX60DD002442 | LOC104505342[nr]\|PIK3CB[hs] |
| AMEX60DD003571 | BNC1 |
| AMEX60DD031856 | LOC115466076[nr]\|PPAN[hs] |
| AMEX60DD000711 | RPH3A |
| AMEX60DD051677 | MCU |
| AMEX60DD049490 | COL[nr]\|MMP1[hs] |
| AMEX60DD012037 | ATP6V1D |
| AMEX60DD030744 | SEPTIN9 |
| AMEX60DD045658 | UGDH |
| AMEX60DD021917 | LYPA_23C006077[nr]\|CYCS[hs] |
| AMEX60DD008092 | LOC111947684[nr] |
| AMEX60DD020312 | COX1 |
| AMEX60DD042623 | AMEX60DD042623 |
| AMEX60DD028032 | LOC102349312[nr]\|CLDN6[hs] |
| AMEX60DD037662 | XPNPEP2 |
| AMEX60DD042395 | FAM169A |
| AMEX60DD014129 | LOC115480034[nr]\|KEAP1[hs] |

| | |
|---|---|
| AMEX60DD023785 | PRICKLE2.S[nr]\|PRICKLE2[hs] |
| AMEX60DD056211 | MARCHF4.S[nr]\|MARCHF4[hs] |
| AMEX60DDU001008708 | TUBA3E[nr]\|TUBA1A[hs] |
| AMEX60DD054262 | CLDN3.L[nr]\|CLDN4[hs] |
| AMEX60DD033244 | ODC1.L[nr]\|ODC1[hs] |
| AMEX60DD027743 | CSNK1A1 |
| AMEX60DD000658 | ATP2A2[hs] |
| AMEX60DD014897 | SHC1 |
| AMEX60DDU001014198 | AMEX60DDU001014198 |
| AMEX60DD034751 | AMEX60DD034751 |
| AMEX60DD021080 | LOC111559199[nr] |
| AMEX60DD023882 | LOC111559199[nr] |
| AMEX60DD026627 | LOC111559199[nr] |
| AMEX60DD038054 | EEPD1 |
| AMEX60DD047359 | GRIK1 |
| AMEX60DD056183 | VMD2[nr] |
| AMEX60DD007307 | RAD9A |
| AMEX60DD024445 | LOC107388308[nr] |
| AMEX60DD056264 | LOC115473985[nr]\|PNKD[hs] |
| AMEX60DD050361 | HMCN2[hs] |
| AMEX60DD044773 | DR999_PMT00037[nr]\|NDST3[hs] |
| AMEX60DD018235 | AMEX60DD018235 |
| AMEX60DD026745 | AMEX60DD026745 |
| AMEX60DD030587 | AMEX60DD030587 |
| AMEX60DD030971 | AMEX60DD030971 |
| AMEX60DD014849 | THBS3 |
| AMEX60DD042454 | LOC114892938[nr]\|SMN1[hs] |
| AMEX60DD027892 | DR999_PMT17282[nr]\|TMED9[hs] |
| AMEX60DD046110 | AMEX60DD046110 |
| AMEX60DD032577 | LOC103307378[nr]\|EXT1[hs] |
| AMEX60DD011656 | AMEX60DD011656 |
| AMEX60DD038366 | DUSP22 |
| AMEX60DD037566 | CYSLTR1 |
| AMEX60DD031451 | SYNGR2 |
| AMEX60DD009873 | CCDC43 |
| AMEX60DD001580 | FNDC3B |
| AMEX60DD037407 | FGF13 |
| AMEX60DDU001013240 | AMEX60DDU001013240 |
| AMEX60DD048217 | ERCC5 |
| AMEX60DD056407 | TMEM198 |
| AMEX60DDU001009307 | AMEX60DDU001009307 |
| AMEX60DD010513 | NEU1 |
| AMEX60DD014386 | TCF3 |
| AMEX60DD022058 | CNTNAP2 |
| AMEX60DD020250 | RBFOX1 |

| | |
|---|---|
| AMEX60DD000559 | CCDC92 |
| AMEX60DD031869 | LOC102457841[nr] |
| AMEX60DD008649 | RNPEP |
| AMEX60DD003426 | PARP16 |
| AMEX60DD037340 | AMEX60DD037340 |
| AMEX60DD038458 | AMEX60DD038458 |
| AMEX60DD035708 | TRMT6 |
| AMEX60DD029314 | CSF2RB |
| AMEX60DD049701 | DR999_PMT02237[nr]\|GAB2[hs] |
| AMEX60DD052111 | DHRS3 |
| AMEX60DD004181 | AMEX60DD004181 |
| AMEX60DD010939 | ATAT1 |
| AMEX60DD036506 | LOC101953621[nr]\|SPTBN1[hs] |
| AMEX60DD039416 | PRELID3A[nr]\|PRELID3B[hs] |
| AMEX60DD032626 | KIF3C |
| AMEX60DDU001004799 | LOC112545658[nr] |
| AMEX60DDU001024674 | AMEX60DDU001024674 |
| AMEX60DD007070 | RTCB |
| AMEX60DD011908 | LOC108701822[nr] |
| AMEX60DD002188 | AMEX60DD002188 |
| AMEX60DD043778 | CORO2A |
| AMEX60DD022164 | ITGA8 |
| AMEX60DD010178 | HOXB9[hs] |
| AMEX60DD043028 | AMEX60DD043028 |
| AMEX60DD026916 | PSMA7 |
| AMEX60DD004084 | MYO1E |
| AMEX60DD039505 | RIOK3 |
| AMEX60DD047414 | LOC112114227[nr]\|MRPL39[hs] |
| AMEX60DD054444 | LOC105935954[nr] |
| AMEX60DD000617 | AMEX60DD000617 |
| AMEX60DD026729 | LOC115457683[nr]\|A2ML1[hs] |
| AMEX60DD040941 | PRDM9 |
| AMEX60DD007125 | CCDC86 |
| AMEX60DD002422 | EOD39_7363[nr]\|EPHA4[hs] |
| AMEX60DD023550 | LMCD1 |
| AMEX60DD033897 | UFL1 |
| AMEX60DDU001002081 | LOC106702273[nr] |
| AMEX60DD029992 | TMBIM6 |
| AMEX60DD009753 | METTL2A |
| AMEX60DD051312 | GNB1[hs] |
| AMEX60DD015334 | CDH11.L[nr]\|CDH11[hs] |
| AMEX60DD025725 | ACTG1[hs] |
| AMEX60DD021407 | HHATL |
| AMEX60DD032638 | SLC5A6 |
| AMEX60DD054228 | AMEX60DD054228 |

| | |
| --- | --- |
| AMEX60DD049301 | GPR12 |
| AMEX60DD013557 | SBNO2 |
| AMEX60DD027573 | LOC114599611[nr] |
| AMEX60DD045762 | PARPI_0009075[nr] |
| AMEX60DD025395 | GANAB |
| AMEX60DD010866 | TAP1[nr]\|ABCB9[hs] |
| AMEX60DDU001006983 | PARPI_0014716[nr] |
| AMEX60DD034469 | AMEX60DD034469 |
| AMEX60DD039599 | LOC115085311[nr]\|DSC2[hs] |
| AMEX60DD028745 | NSG2 |
| AMEX60DD000533 | MONAX_5E024994[nr]\|VMP1[hs] |
| AMEX60DD036067 | BATF3[hs] |
| AMEX60DD024430 | AMEX60DD024430 |
| AMEX60DDU001035903 | AMEX60DDU001035903 |
| AMEX60DD039649 | AMEX60DD039649 |
| AMEX60DD001662 | MCF2L2 |
| AMEX60DDU001029274 | AMEX60DDU001029274 |
| AMEX60DD033400 | AMEX60DD033400 |
| AMEX60DD013845 | B3GNT3 |
| AMEX60DD013359 | AMEX60DD013359 |
| AMEX60DD022725 | AMEX60DD022725 |
| AMEX60DD034380 | SYNE1 |
| AMEX60DD006339 | NRCAM |
| AMEX60DDU001000183 | LOC115080931[nr] |
| AMEX60DD002668 | LOC115657929[nr]\|HES6[hs] |
| AMEX60DD002460 | LOC115478729[nr]\|DAW1[hs] |
| AMEX60DD043582 | SRP72[nr] |
| AMEX60DD019979 | LOC106033057[nr] |
| AMEX60DD050510 | AMEX60DD050510 |
| AMEX60DD002596 | ADAM9 |
| AMEX60DD049521 | AMEX60DD049521 |
| AMEX60DD037204 | GRIA3 |
| AMEX60DD003057 | NPPC4[nr]\|NPPC[hs] |
| AMEX60DDU001029788 | AMEX60DDU001029788 |
| AMEX60DD018661 | XPR1 |
| AMEX60DDU001027096 | AMEX60DDU001027096 |
| AMEX60DD011234 | KCNK10 |
| AMEX60DD023313 | QARS1[nr] |
| AMEX60DD011530 | INAFM2 |
| AMEX60DD051013 | AMEX60DD051013 |
| AMEX60DD028160 | TRIM69[hs] |
| AMEX60DD055654 | GAD1 |
| AMEX60DD019334 | PDE4B |
| AMEX60DDU001031896 | LOC101998896[nr] |
| AMEX60DD032581 | LOC115088242[nr]\|EXT1[hs] |

| | |
|---|---|
| AMEX60DDU001000439 | AMEX60DDU001000439 |
| AMEX60DD030218 | LOC115079872[nr] |
| AMEX60DD049522 | LOC104074128[nr]\|CNTN5[hs] |
| AMEX60DD054109 | DDX52[nr] |
| AMEX60DD017210 | LOC115459664[nr] |
| AMEX60DD016351 | LOC108800660[nr]\|NUCB1[hs] |
| AMEX60DDU001000993 | LOC115079518[nr]\|C11ORF96[hs] |
| AMEX60DD030219 | ARAP3 |
| AMEX60DD025340 | LOC114595149[nr] |
| AMEX60DD024828 | LOC115641418[nr]\|SYMPK[hs] |
| AMEX60DD038591 | VSTM2A |
| AMEX60DD041780 | MBD2 |
| AMEX60DD005765 | MAN1C1 |
| AMEX60DD030813 | LOC115473333[nr] |
| AMEX60DDU001026028 | AMEX60DDU001026028 |
| AMEX60DD032704 | LOC115088205[nr] |
| AMEX60DD004967 | AMEX60DD004967 |
| AMEX60DD037517 | KLHL13[nr]\|KLHL9[hs] |
| AMEX60DD047250 | RCAN1[nr] |
| AMEX60DD000126 | YPEL1.L[nr]\|YPEL1[hs] |
| AMEX60DD039174 | NEDD9 |
| AMEX60DDU001035750 | AMEX60DDU001035750 |
| AMEX60DD051293 | TMEM240 |
| AMEX60DD035514 | NHSL1 |
| AMEX60DD011064 | CEP170B |
| AMEX60DD055974 | TMEM163 |
| AMEX60DD025330 | ESRRA[nr]\|ESRRG[hs] |
| AMEX60DD043209 | OSTF1 |
| AMEX60DD033591 | AMEX60DD033591 |
| AMEX60DD019531 | TMEM205 |
| AMEX60DD000573 | RILPL1 |
| AMEX60DD044481 | PARPI_0004340[nr]\|ELAVL2[hs] |
| AMEX60DD038716 | LOC107583309[nr] |
| AMEX60DD034598 | PCNX2 |
| AMEX60DDU001040537 | LOC106705729[nr] |
| AMEX60DD018631 | GLUL-LIKE.1[nr]\|GLUL[hs] |
| AMEX60DD055153 | PTH2R.S[nr]\|PTH2R[hs] |
| AMEX60DD033880 | KLHL32 |
| AMEX60DD053480 | HSP70[nr]\|HSPA8[hs] |
| AMEX60DD018318 | GCLM |
| AMEX60DD050899 | NPDC1 |
| AMEX60DD002514 | MAK16 |
| AMEX60DD018914 | ADGRL2 |
| AMEX60DD046448 | NOP56 |
| AMEX60DD034656 | TBPL1 |

| | |
|---|---|
| AMEX60DD034015 | AMEX60DD034015 |
| AMEX60DD024881 | LOC115072913[nr]\|RTN2[hs] |
| AMEX60DD022853 | AMEX60DD022853 |
| AMEX60DDU001015337 | AB205_0193560[nr]\|MAP3K13[hs] |
| AMEX60DD043875 | WDFY3 |
| AMEX60DD007499 | ABCD2 |
| AMEX60DD004657 | VWCE |
| AMEX60DD037944 | PDCD6IP[nr] |
| AMEX60DD025178 | CAPN1.L[nr]\|CAPN1[hs] |
| AMEX60DD052120 | AMEX60DD052120 |
| AMEX60DDU001033545 | LOC115475053[nr] |
| AMEX60DD047713 | EFNB2 |
| AMEX60DD000740 | AMEX60DD000740 |
| AMEX60DD051178 | SLC25A33 |
| AMEX60DD032534 | GPN1 |
| AMEX60DD032258 | LOC109916227[nr]\|KCTD1[hs] |
| AMEX60DDU001017807 | AMEX60DDU001017807 |
| AMEX60DD048651 | TMEM47 |
| AMEX60DD045242 | PALLD[nr] |
| AMEX60DD021683 | LOC101932042[nr]\|IDI1[hs] |
| AMEX60DD025219 | CHRM1[nr]\|CHRM3[hs] |
| AMEX60DD027680 | AMEX60DD027680 |
| AMEX60DD033393 | DLGAP2[hs] |
| AMEX60DD007975 | LOC105910433[nr] |
| AMEX60DD001143 | AMEX60DD001143 |
| AMEX60DD025698 | AMEX60DD025698 |
| AMEX60DD013848 | AMEX60DD013848 |
| AMEX60DD016092 | GRAMD1A |
| AMEX60DD026998 | AMEX60DD026998 |
| AMEX60DD030961 | LRRC59 |
| AMEX60DD008787 | SMPD2 |
| AMEX60DD026313 | LOC105357518[nr] |
| AMEX60DD016280 | LOC115080229[nr]\|BAX[hs] |
| AMEX60DDU001021808 | AAES_182476[nr]\|SI[hs] |
| AMEX60DD040282 | OXR1 |
| AMEX60DD052293 | D4764_04G0009950[nr] |
| AMEX60DD000536 | AMEX60DD000536 |
| AMEX60DD045838 | CPEB2 |
| AMEX60DD018756 | CLCA2 |
| AMEX60DD013988 | DR999_PMT10761[nr]\|SUGP2[hs] |
| AMEX60DD019862 | TMEM53.L[nr]\|TMEM53[hs] |
| AMEX60DD030697 | MYH10 |
| AMEX60DDU001005665 | ITGA5 |
| AMEX60DD055280 | C6H3ORF70[nr]\|C3ORF70[hs] |
| AMEX60DD016851 | NES |

| | |
|---|---|
| AMEX60DD048345 | FILIP1L[nr] |
| AMEX60DD042540 | MEF2C |
| AMEX60DDU001018578 | LOC111947684[nr] |
| AMEX60DD008938 | WDR77 |
| AMEX60DD054563 | AMEX60DD054563 |
| AMEX60DD002357 | LOC115463686[nr]\|A4GNT[hs] |
| AMEX60DD021840 | AMEX60DD021840 |
| AMEX60DD026045 | ANAPC15 |
| AMEX60DDU001010785 | AMEX60DDU001010785 |
| AMEX60DD038771 | CCT5 |
| AMEX60DD027554 | LOC105357518[nr] |
| AMEX60DD047559 | BLZF1 |
| AMEX60DD054651 | RPS6KB1 |
| AMEX60DD029773 | KIF5A |
| AMEX60DD030224 | RELL2 |
| AMEX60DD001183 | TAB3 |
| AMEX60DD045864 | WDR1 |
| AMEX60DD027480 | SLC35C2 |
| AMEX60DD040051 | CALB1[nr] |
| AMEX60DD055558 | AMEX60DD055558 |
| AMEX60DD050168 | CADR_000018872[nr] |
| AMEX60DD000703 | TRAFD1 |
| AMEX60DD031997 | DR999_PMT16444[nr]\|PRKCSH[hs] |
| AMEX60DD042172 | PLK2 |
| AMEX60DDU001003000 | CDV3 |
| AMEX60DD014693 | AMEX60DD014693 |
| AMEX60DD025555 | LOC108802823[nr]\|DUSP9[hs] |
| AMEX60DDU001035904 | AMEX60DDU001035904 |
| AMEX60DD019434 | FGGY |
| AMEX60DD051109 | DRAXIN |
| AMEX60DD012738 | EIF4A1 |
| AMEX60DD055624 | AMEX60DD055624 |
| AMEX60DD000935 | PES1 |
| AMEX60DDU001031021 | AMEX60DDU001031021 |
| AMEX60DD011029 | BTBD6[nr] |
| AMEX60DD055622 | CHN1 |
| AMEX60DD047799 | CRACDL |
| AMEX60DD041603 | NOL6 |
| AMEX60DD029068 | HNRNPH1 |
| AMEX60DD015168 | AMEX60DD015168 |
| AMEX60DD040156 | PTDSS1 |
| AMEX60DD026049 | AMEX60DD026049 |
| AMEX60DD053978 | AMEX60DD053978 |
| AMEX60DDU001002710 | PMEPA1 |
| AMEX60DDU001000228 | AMEX60DDU001000228 |

| | |
|---|---|
| AMEX60DD041353 | LOC101935596[nr]\|B3GALT5[hs] |
| AMEX60DD052548 | PRKG1 |
| AMEX60DDU001032944 | EXOC3L2[nr] |
| AMEX60DD025568 | PARPI_0025607[nr]\|SRPK3[hs] |
| AMEX60DD028792 | SH3RF2 |
| AMEX60DD007885 | LOC115478395[nr]\|LOC340211[hs] |
| AMEX60DD013399 | AP1S1 |
| AMEX60DD021794 | ITGB1 |
| AMEX60DD049463 | KBTBD3 |
| AMEX60DD028946 | JADE2 |
| AMEX60DD014133 | SSBP4[nr]\|SSBP3[hs] |
| AMEX60DD040491 | AMEX60DD040491 |
| AMEX60DDU001003187 | AMEX60DDU001003187 |
| AMEX60DDU001003402 | N/A |
| AMEX60DD046192 | MAVS |
| AMEX60DD009548 | LOC102355635[nr]\|CHMP4A[hs] |
| AMEX60DD003590 | LOC115075205[nr]\|GATM[hs] |
| AMEX60DDU001039001 | LOC104014593[nr]\|STOML2[hs] |
| AMEX60DD031946 | TMEM205 |
| AMEX60DD036065 | AMEX60DD036065 |
| AMEX60DD033938 | MAP3K7 |
| AMEX60DD042921 | NKCC1[nr]\|SLC12A2[hs] |
| AMEX60DD045399 | SNX25 |
| AMEX60DD041170 | LOC115086019[nr]\|GIMAP4[hs] |
| AMEX60DD051985 | SHLD2 |
| AMEX60DD055956 | DARS1 |
| AMEX60DD054950 | CRK |
| AMEX60DD025140 | SLC29A2 |
| AMEX60DD009868 | ADAM11 |
| AMEX60DD031881 | AMEX60DD031881 |
| AMEX60DD053762 | LAYN |
| AMEX60DDU001039754 | LOC115095888[nr] |
| AMEX60DD054654 | MONAX_5E024994[nr]\|VMP1[hs] |
| AMEX60DD037656 | ZDHHC9.L[nr]\|ZDHHC9[hs] |
| AMEX60DD045152 | TMEM144.L[nr]\|TMEM144[hs] |
| AMEX60DD049674 | CC90B[nr]\|CCDC90B[hs] |
| AMEX60DD037298 | TBC1D8B |
| AMEX60DD043543 | GSONMT00027580001[nr]\|LOC340211[hs] |
| AMEX60DD001403 | GFPT1 |
| AMEX60DD001186 | AIFM3 |
| AMEX60DD006914 | ADIPOR2[hs] |
| AMEX60DD000337 | SMARCB1 |
| AMEX60DD011910 | OIP5 |
| AMEX60DD025103 | YIF1A |
| AMEX60DD020701 | PDGFA |

| | |
|---|---|
| AMEX60DD056732 | LOC103305723[nr]\|ZNF420[hs] |
| AMEX60DD041569 | SIGMAR1 |
| AMEX60DD026743 | RIMKLB |
| AMEX60DD017110 | CBFA2T3 |
| AMEX60DD003825 | LOC112117232[nr]\|ISLR2[hs] |
| AMEX60DD049293 | LNX2 |
| AMEX60DDU001037359 | PARPI_0017348[nr] |
| AMEX60DD009964 | NGFR |
| AMEX60DD002457 | AMEX60DD002457 |
| AMEX60DD008342 | AMIGO2 |
| AMEX60DD049465 | MONAX_5E041400[nr]\|GRIA4[hs] |
| AMEX60DD001190 | AMEX60DD001190 |
| AMEX60DD052063 | EPHB2 |
| AMEX60DD030802 | AMEX60DD030802 |
| AMEX60DD049871 | AMEX60DD049871 |
| AMEX60DD047460 | CXADR |
| AMEX60DD045773 | PPARGC1A[nr] |
| AMEX60DD028895 | ACSL6 |
| AMEX60DD035137 | HS3ST5 |
| AMEX60DD006654 | EPS8 |
| AMEX60DD014073 | LOC106702273[nr]\|ENV[hs] |
| AMEX60DD016087 | SCN1B |
| AMEX60DD043884 | ARHGAP24 |
| AMEX60DD038872 | PIGM |
| AMEX60DD023169 | ALAS1 |
| AMEX60DD012757 | LOC115078783[nr]\|SAT2[hs] |
| AMEX60DD033364 | AMEX60DD033364 |
| AMEX60DD012784 | LOC115077971[nr]\|PLSCR1[hs] |
| AMEX60DD050654 | NACC2 |
| AMEX60DD040236 | RRM2B |
| AMEX60DD041532 | PHF24 |
| AMEX60DD001000 | LOC104575523[nr]\|EWSR1[hs] |
| AMEX60DD039021 | GABBR2 |
| AMEX60DD049338 | FGF9 |
| AMEX60DD022637 | LOC110511937[nr]\|ZNRF2[hs] |
| AMEX60DD036063 | AMEX60DD036063 |
| AMEX60DD040758 | PUF60 |
| AMEX60DDU001012359 | AMEX60DDU001012359 |
| AMEX60DD004572 | PTS[nr] |
| AMEX60DD028341 | AMEX60DD028341 |
| AMEX60DD026213 | LOC115083432[nr]\|ABCF2[hs] |
| AMEX60DD044227 | AMEX60DD044227 |
| AMEX60DD010501 | AMEX60DD010501 |
| AMEX60DD011811 | CDKL1 |
| AMEX60DD034930 | LOC102454421[nr]\|RPS6KA2[hs] |

| | |
| --- | --- |
| AMEX60DD035608 | LOC102575296[nr]\|TASP1[hs] |
| AMEX60DD021486 | AMEX60DD021486 |
| AMEX60DDU001005984 | TERT |
| AMEX60DD015538 | SF3B3[nr] |
| AMEX60DD003564 | ADAMTSL3 |
| AMEX60DD046270 | DYSF |
| AMEX60DD048227 | LOC104556249[nr]\|MOSPD2[hs] |
| AMEX60DD049270 | MTUS2 |
| AMEX60DD030016 | CCNJL[nr]\|CCNJ[hs] |
| AMEX60DD000616 | PARPI_0014259[nr] |
| AMEX60DD011796 | TMEM229B.L[nr]\|TMEM229B[hs] |
| AMEX60DD005055 | AMEX60DD005055 |
| AMEX60DDU001036387 | AMEX60DDU001036387 |
| AMEX60DDU001003681 | LOC106702273[nr] |
| AMEX60DD001788 | SLITRK3 |
| AMEX60DD052048 | SLC2A1 |
| AMEX60DDU001021652 | AMEX60DDU001021652 |
| AMEX60DD006032 | PEF1 |
| AMEX60DDU001006911 | AMEX60DDU001006911 |
| AMEX60DD037655 | UTP14A |
| AMEX60DD049395 | ARHGAP20 |
| AMEX60DD016806 | AMEX60DD016806 |
| AMEX60DD002516 | RNF122 |
| AMEX60DD008704 | KCNA2 |
| AMEX60DD023920 | AMEX60DD023920 |
| AMEX60DD000638 | ASZ78_002063[nr]\|RHOF[hs] |
| AMEX60DD022301 | HDAC9 |
| AMEX60DDU001008993 | AMEX60DDU001008993 |
| AMEX60DD044272 | GSONMT00067160001[nr]\|H2AZ1[hs] |
| AMEX60DD010585 | LOC115466229[nr]\|TRAF3[hs] |
| AMEX60DDU001032509 | LOC116039121[nr]\|LOC105377641[hs] |
| AMEX60DD004898 | SLC13A4[hs] |
| AMEX60DD041347 | TMEM8B |
| AMEX60DD053209 | AMEX60DD053209 |
| AMEX60DD024298 | MRPS12 |
| AMEX60DD043318 | PRUNE2 |
| AMEX60DD000157 | AMEX60DD000157 |
| AMEX60DD008073 | PLXNA4 |
| AMEX60DDU001010394 | RAP2A.S[nr]\|RAP2A[hs] |
| AMEX60DD016805 | LOC115077968[nr]\|RAB11A[hs] |
| AMEX60DD051157 | LOC115482563[nr] |
| AMEX60DD017290 | LENG9 |
| AMEX60DD001387 | TIA1 |
| AMEX60DD002741 | LOC115098990[nr]\|GPR35[hs] |
| AMEX60DD054896 | POLDIP2 |

| | |
|---|---|
| AMEX60DD022090 | FAM126A |
| AMEX60DD009987 | MEOX1 |
| AMEX60DD023703 | CACNA1D |
| AMEX60DD011035 | JAG2 |
| AMEX60DD053906 | FXYD6 |
| AMEX60DD013962 | AB205_0163870[nr]\|LOC57797[hs] |
| AMEX60DD020820 | ZNF598 |
| AMEX60DD018678 | LOC115100149[nr]\|ADAMTSL2[hs] |
| AMEX60DD039700 | AQP4 |
| AMEX60DD026106 | LRRC61 |
| AMEX60DD007959 | ATP6V1F |
| AMEX60DD042560 | MBLAC2 |
| AMEX60DDU001033127 | AMEX60DDU001033127 |
| AMEX60DDU001025367 | AMEX60DDU001025367 |
| AMEX60DD036470 | LRRC73 |
| AMEX60DD041755 | MAPK4 |
| AMEX60DD003038 | AMEX60DD003038 |
| AMEX60DDU001040367 | AMEX60DDU001040367 |
| AMEX60DD007744 | LTA4H[nr] |
| AMEX60DD052613 | LGI1 |
| AMEX60DD045912 | LOC104348961[nr]\|PPP2R2C[hs] |
| AMEX60DD008616 | CSRP1 |
| AMEX60DD028992 | KDM1A |
| AMEX60DD031287 | TTYH2 |
| AMEX60DD011800 | PLEKHH1 |
| AMEX60DD045372 | ING2 |
| AMEX60DD028122 | HBG2[hs] |
| AMEX60DD054478 | PRKRIP1 |
| AMEX60DD010179 | N/A |
| AMEX60DDU001000690 | PEX19 |
| AMEX60DD045416 | TLR3[hs] |
| AMEX60DD001611 | ZMAT3 |
| AMEX60DD006539 | RIC8B |
| AMEX60DD009236 | AHCYL1 |
| AMEX60DD037136 | KCNE5[hs] |
| AMEX60DD001416 | ARHGAP25 |
| AMEX60DD034084 | CRYBG1 |
| AMEX60DD035379 | KIAA1841 |
| AMEX60DD002880 | PLAT[nr] |
| AMEX60DD000596 | ABCB9 |
| AMEX60DD019142 | RPAP2 |
| AMEX60DD005432 | LOC106484210[nr] |
| AMEX60DD046213 | SLC4A11[hs] |
| AMEX60DD004057 | LOC108802658[nr]\|CHRNA5[hs] |
| AMEX60DDU001008941 | ABCB6 |

| | |
| --- | --- |
| AMEX60DD035064 | ABHD12 |
| AMEX60DD027670 | AMEX60DD027670 |
| AMEX60DD052824 | AMEX60DD052824 |
| AMEX60DDU001023735 | AMEX60DDU001023735 |
| AMEX60DD017429 | TFPT |
| AMEX60DD030230 | LOC115081986[nr]\|PCDHGA5[hs] |
| AMEX60DD010907 | LOC115466179[nr]\|TAP1[hs] |
| AMEX60DDU001001345 | MAP6 |
| AMEX60DD025837 | EEF2K |
| AMEX60DD019060 | PARPI_0004405[nr]\|LMO4[hs] |
| AMEX60DD005310 | AMEX60DD005310 |
| AMEX60DD035267 | CEP170 |
| AMEX60DD001512 | LOC115099210[nr]\|CAMK2N2[hs] |
| AMEX60DDU001007391 | AMEX60DDU001007391 |
| AMEX60DD049638 | ME3[nr] |
| AMEX60DD012136 | RASGRP1 |
| AMEX60DDU001002662 | N305_00261[nr]\|PEX5L[hs] |
| AMEX60DD001499 | DR999_PMT18881[nr]\|ABCF3[hs] |
| AMEX60DD025572 | SRPK2[nr]\|SRPK3[hs] |
| AMEX60DD010242 | SRCIN1 |
| AMEX60DD028829 | GNPDA1 |
| AMEX60DD048811 | MYCBP2 |
| AMEX60DD046238 | AP5S1 |
| AMEX60DD010659 | AMEX60DD010659 |
| AMEX60DD011304 | LOC115081985[nr] |
| AMEX60DD030319 | MAT2B |
| AMEX60DD027917 | GFRA3[nr] |
| AMEX60DD030299 | GABRG2 |
| AMEX60DDU001009407 | LOC107983103[nr] |
| AMEX60DD037069 | UPRT |
| AMEX60DD005436 | SNRNP40 |
| AMEX60DDU001032059 | AMEX60DDU001032059 |
| AMEX60DD011358 | HSP90AA1 |
| AMEX60DD044199 | LOC108710849[nr]\|ADH1A[hs] |
| AMEX60DD052032 | TSPAN14 |
| AMEX60DD016804 | MEX3A |
| AMEX60DD028659 | AMEX60DD028659 |
| AMEX60DD005088 | AMEX60DD005088 |
| AMEX60DDU001042029 | AMEX60DDU001042029 |
| AMEX60DD051520 | LOC112959578[nr]\|DDX19B[hs] |
| AMEX60DD037778 | TMSB15A |
| AMEX60DD043730 | FRAS1 |
| AMEX60DD049491 | LOC115091995[nr]\|MMP13[hs] |
| AMEX60DD032631 | LOC115467008[nr]\|HADHA[hs] |
| AMEX60DDU001017065 | AMEX60DDU001017065 |

| | |
| --- | --- |
| AMEX60DD029290 | CSNK1E |
| AMEX60DD032011 | LDLR |
| AMEX60DD024926 | SCYL1 |
| AMEX60DD009079 | CGPICR_000367[nr] |
| AMEX60DD025027 | AMEX60DD025027 |
| AMEX60DD015049 | RAB13 |
| AMEX60DD029200 | ADSL[nr] |
| AMEX60DD021546 | NMRAL1[nr] |
| AMEX60DD020337 | XPO6 |
| AMEX60DD038431 | DTNBP1 |
| AMEX60DDU001009858 | AMEX60DDU001009858 |
| AMEX60DD018245 | BRINP2 |
| AMEX60DD021550 | AMEX60DD021550 |
| AMEX60DD049694 | TENM4 |
| AMEX60DD046379 | LOC115462128[nr]\|KAZALD1[hs] |
| AMEX60DD024327 | LOC106701779[nr]\|ZFP36L1[hs] |
| AMEX60DD000640 | TMEM120B |
| AMEX60DDU001029411 | LOC113407086[nr]\|CPNE8[hs] |
| AMEX60DD003743 | SLC12A1 |
| AMEX60DD001828 | SHOX2 |
| AMEX60DD054746 | CTNS |
| AMEX60DD033576 | LOC101395053[nr]\|B3GAT2[hs] |
| AMEX60DD023726 | WNT-5A[nr]\|WNT5A[hs] |
| AMEX60DD051898 | PARPI_0003339[nr]\|VSIR[hs] |
| AMEX60DD032620 | DTNB |
| AMEX60DD038997 | CLPTM1L |
| AMEX60DD037878 | ENOX2 |
| AMEX60DD012105 | AMEX60DD012105 |
| AMEX60DD050479 | CACFD1 |
| AMEX60DD042957 | NFIL3 |
| AMEX60DD051116 | DISP3 |
| AMEX60DD048038 | FHL2 |
| AMEX60DD039501 | CABLES1 |
| AMEX60DD025432 | G6PD[hs] |
| AMEX60DD011913 | NUSAP1 |
| AMEX60DD042771 | FEM1C |
| AMEX60DDU001032872 | AMEX60DDU001032872 |
| AMEX60DD031879 | LOC102354234[nr]\|PDE4B[hs] |
| AMEX60DD042958 | NFIL3 |
| AMEX60DDU001037243 | AMEX60DDU001037243 |
| AMEX60DD031816 | PIN1 |
| AMEX60DD010014 | PLEKHH3[nr]\|MYO10[hs] |
| AMEX60DD009759 | GOSR2.L[nr]\|GOSR2[hs] |
| AMEX60DD034088 | PRDM1 |
| AMEX60DD014257 | LRG1 |

| | |
|---|---|
| AMEX60DD042880 | ZNF608 |
| AMEX60DD018672 | LOC113407225[nr] |
| AMEX60DD034503 | TRIM67[hs] |
| AMEX60DD054514 | LOC115482106[nr]\|PGAP4[hs] |
| AMEX60DD006658 | STRAP.L[nr]\|STRAP[hs] |
| AMEX60DDU001010306 | SH3GLB1 |
| AMEX60DDU001004852 | AMEX60DDU001004852 |
| AMEX60DD017785 | HSDL1 |
| AMEX60DD023368 | LOC103176676[nr]\|H2AC21[hs] |
| AMEX60DD001341 | OGDH |
| AMEX60DD001362 | AEBP1 |
| AMEX60DD056545 | AMEX60DD056545 |
| AMEX60DD013396 | SERPINE1 |
| AMEX60DD009975 | DUSP3[nr] |
| AMEX60DD046296 | LLAP_1242[nr]\|CCT7[hs] |
| AMEX60DD018320 | CAMSAP2 |
| AMEX60DD034509 | PSMB1 |
| AMEX60DDU001000022 | DR999_PMT06509[nr]\|UGCG[hs] |
| AMEX60DDU001023347 | LOC112547415[nr] |
| AMEX60DD056258 | LOC108783876[nr]\|KRT8[hs] |
| AMEX60DD007224 | BAAT |
| AMEX60DD048029 | LOC111559199[nr] |
| AMEX60DD016340 | LOC108697799[nr] |
| AMEX60DD027679 | SLC12A5 |
| AMEX60DD026756 | AMEX60DD026756 |
| AMEX60DD032548 | LOC115088252[nr]\|RNF19B[hs] |
| AMEX60DDU001039769 | LOC108698892[nr]\|LOC105373926[hs] |
| AMEX60DD030433 | DR999_PMT01814[nr]\|ETF1[hs] |
| AMEX60DD017326 | LOC108798327[nr]\|BAIAP2[hs] |
| AMEX60DD030925 | HID1 |
| AMEX60DD043855 | HELQ |
| AMEX60DD008650 | LOC115481879[nr] |
| AMEX60DD042636 | RIOK2 |
| AMEX60DD050751 | STRBP[nr] |
| AMEX60DDU001014365 | AMEX60DDU001014365 |
| AMEX60DD007821 | CCT2 |
| AMEX60DD008233 | RASSF3 |
| AMEX60DD039963 | ZC2HC1A |
| AMEX60DD000802 | TRPV4 |
| AMEX60DD052394 | RCC2.L[nr]\|RCC2[hs] |
| AMEX60DD038221 | AMEX60DD038221 |
| AMEX60DD045721 | LOC104553538[nr]\|PCDH7[hs] |
| AMEX60DD050102 | APBB1 |
| AMEX60DD052750 | LOC109922124[nr]\|NFKBIE[hs] |
| AMEX60DD047001 | GAP43 |

| | |
| --- | --- |
| AMEX60DD012215 | SNX6 |
| AMEX60DD051456 | GPR153[hs] |
| AMEX60DD000530 | RAB35 |
| AMEX60DD013533 | LOC115097470[nr] |
| AMEX60DD043563 | SEC31A |
| AMEX60DD005872 | SNIP1 |
| AMEX60DD049304 | WASF3[nr] |
| AMEX60DD030522 | ARHGDIB |
| AMEX60DD033236 | MTHFS |
| AMEX60DD032716 | GPR75 |
| AMEX60DD053099 | PDCD4 |
| AMEX60DD023759 | ARF4 |
| AMEX60DD036557 | SMAX5B_016100[nr] |
| AMEX60DD011831 | ABHD12B |
| AMEX60DD038561 | CUNH6ORF62[nr]\|C6ORF62[hs] |
| AMEX60DDU001016800 | GSONMT00027580001[nr]\|LOC340211[hs] |
| AMEX60DD008227 | TMBIM4[nr] |
| AMEX60DD033491 | DST |
| AMEX60DD013095 | AMEX60DD013095 |
| AMEX60DD021331 | AMEX60DD021331 |
| AMEX60DD004311 | LOC115079285[nr] |
| AMEX60DD052160 | VCL |
| AMEX60DD037584 | LOC114026362[nr]\|CHMP1B[hs] |
| AMEX60DD010657 | AMEX60DD010657 |
| AMEX60DDU001020094 | LOC111606787[nr]\|ENV[hs] |
| AMEX60DDU001010595 | LOC112543511[nr] |
| AMEX60DD001301 | SLC20A1 |
| AMEX60DD013364 | AMEX60DD013364 |
| AMEX60DD036134 | SLC30A10 |
| AMEX60DD045406 | PDLIM3[hs] |
| AMEX60DD035704 | CHGB |
| AMEX60DD027257 | LOC108702639[nr]\|AIG1[hs] |
| AMEX60DD032691 | OTOF |
| AMEX60DD042600 | AMEX60DD042600 |
| AMEX60DD003876 | ARIH1[nr] |
| AMEX60DD036045 | LOC108701822[nr]\|MRPL57[hs] |
| AMEX60DDU001000048 | LOC115465794[nr]\|RIOX1[hs] |
| AMEX60DD015618 | LOC115095338[nr]\|SNRK[hs] |
| AMEX60DD037150 | RAB39B |
| AMEX60DD019224 | AMEX60DD019224 |
| AMEX60DD054657 | PTRH2 |
| AMEX60DDU001020661 | LOC115094273[nr] |
| AMEX60DDU001016801 | AMEX60DDU001016801 |
| AMEX60DD010972 | ABCF1 |
| AMEX60DD032568 | DNAJC5G[nr]\|DNAJC5[hs] |

| | |
|---|---|
| AMEX60DD053825 | LOC115158946[nr] |
| AMEX60DD034368 | MAP7 |
| AMEX60DD036774 | LOC114592200[nr]\|ZNF397[hs] |
| AMEX60DD011058 | AMEX60DD011058 |
| AMEX60DD018815 | OLFM3 |
| AMEX60DD008523 | KDM5B |
| AMEX60DDU001009334 | AMEX60DDU001009334 |
| AMEX60DD011090 | MARK3 |
| AMEX60DD043112 | SMARCA2 |
| AMEX60DD014904 | LOC115457460[nr] |
| AMEX60DD007308 | PARPI_0019370[nr] |
| AMEX60DDU001011897 | AMEX60DDU001011897 |
| AMEX60DD009332 | RBM23 |
| AMEX60DD023921 | FRMD4B |
| AMEX60DD026201 | COX1 |
| AMEX60DD016612 | AMEX60DD016612 |
| AMEX60DD053574 | APLP2 |
| AMEX60DD002226 | THAP4 |
| AMEX60DD015973 | LOC115075978[nr]\|CRYAB[hs] |
| AMEX60DD033455 | GCLC |
| AMEX60DD025383 | UBXN1 |
| AMEX60DDU001008037 | LOC102870208[nr]\|THOC7[hs] |
| AMEX60DD013358 | PER[nr]\|PER1[hs] |
| AMEX60DDU001017995 | AMEX60DDU001017995 |
| AMEX60DD020288 | DNAJA3 |
| AMEX60DD007563 | AMEX60DD007563 |
| AMEX60DD035585 | IFNGR1 |
| AMEX60DD040127 | AB205_0106180[nr]\|DPY19L4[hs] |
| AMEX60DD005128 | TRAF6 |
| AMEX60DD042202 | ZSWIM6 |
| AMEX60DD031756 | LOC115080919[nr]\|PRR36[hs] |
| AMEX60DD039644 | AMEX60DD039644 |
| AMEX60DD023689 | LOC108704008[nr]\|SDCCAG43[hs] |
| AMEX60DD020076 | EBNA1BP2 |
| AMEX60DD038745 | NSUN2 |
| AMEX60DDU001034294 | AMEX60DDU001034294 |
| AMEX60DD019310 | GADD45A |
| AMEX60DD009989 | ETV4 |
| AMEX60DD037135 | ACSL4.L[nr]\|ACSL4[hs] |
| AMEX60DD014565 | NRTN |
| AMEX60DD048435 | CRYBG3[hs] |
| AMEX60DD042741 | WDR36 |
| AMEX60DD046022 | NAT8L |
| AMEX60DD035285 | ADSS2 |
| AMEX60DD050513 | PBX3 |

| | |
|---|---|
| AMEX60DDU001015010 | SMAX5B_016100[nr] |
| AMEX60DD050060 | RRP8 |
| AMEX60DDU001012393 | LOC107758771[nr] |
| AMEX60DDU001011553 | AMEX60DDU001011553 |
| AMEX60DD033707 | AMEX60DD033707 |
| AMEX60DD027563 | KCNB1[hs] |
| AMEX60DD047520 | CADM2 |
| AMEX60DD045075 | TMEM131L |
| AMEX60DD030709 | NARF |
| AMEX60DD037473 | FAM122B |
| AMEX60DD051832 | NOLC1 |
| AMEX60DD037742 | KLHL4 |
| AMEX60DDU001019914 | AMEX60DDU001019914 |
| AMEX60DD032962 | TNFRSF21 |
| AMEX60DD019435 | AMEX60DD019435 |
| AMEX60DD052966 | SUFU[nr] |
| AMEX60DD045019 | ARHGAP10 |
| AMEX60DD011743 | MDGA2 |
| AMEX60DDU001014870 | AMEX60DDU001014870 |
| AMEX60DD040391 | MAL2 |
| AMEX60DD016515 | LOC115466455[nr]\|MYH10[hs] |
| AMEX60DD054963 | FAM126B |
| AMEX60DD022782 | SATB1 |
| AMEX60DD044469 | LOC106944734[nr] |
| AMEX60DD027064 | DR999_PMT12194[nr]\|SAMD10[hs] |
| AMEX60DD015966 | U2AF1L4[nr] |
| AMEX60DD037121 | PAK3 |
| AMEX60DD045556 | FIP1L1 |
| AMEX60DDU001007550 | LOC106702273[nr]\|ENV[hs] |
| AMEX60DDU001005970 | TERT |
| AMEX60DD010465 | LOC115466338[nr]\|BTN1A1[hs] |
| AMEX60DD020609 | DR999_PMT11604[nr]\|TMC5[hs] |
| AMEX60DD024610 | SHKBP1 |
| AMEX60DDU001002902 | CALU |
| AMEX60DD002881 | PLAT |
| AMEX60DD016948 | AMEX60DD016948 |
| AMEX60DD020426 | IGFALS |
| AMEX60DD021889 | ARHGAP21 |
| AMEX60DD040892 | LOC108802115[nr] |
| AMEX60DD055623 | CHRNA1 |
| AMEX60DD026427 | AMEX60DD026427 |
| AMEX60DD000136 | ASZ78_015360[nr]\|CLDN5[hs] |
| AMEX60DD015725 | B4GALT3 |
| AMEX60DD030455 | HMOX1 |
| AMEX60DD013135 | LOC108698892[nr]\|LOC105373926[hs] |

| | |
|---|---|
| AMEX60DD016994 | AMEX60DD016994 |
| AMEX60DD049757 | AMEX60DD049757 |
| AMEX60DD031706 | DNAJB1 |
| AMEX60DD022394 | CASD1 |
| AMEX60DD006959 | USP18 |
| AMEX60DD031708 | LOC112108798[nr]\|GIPC1[hs] |
| AMEX60DDU001033522 | AMEX60DDU001033522 |
| AMEX60DD001201 | KCNIP3 |
| AMEX60DD038249 | VWC2 |
| AMEX60DD002963 | LOC102352317[nr] |
| AMEX60DD055733 | CSRNP3 |
| AMEX60DDU001009041 | AMEX60DDU001009041 |
| AMEX60DD001927 | SERP1 |
| AMEX60DD029904 | CNPY2 |
| AMEX60DD043416 | ACO1 |
| AMEX60DD030654 | CYP2A13[hs] |
| AMEX60DD005812 | SRSF10 |
| AMEX60DD025602 | NAA10.S[nr]\|NAA10[hs] |
| AMEX60DD025240 | LTBP3 |
| AMEX60DD042658 | AMEX60DD042658 |
| AMEX60DD056044 | FAIM |
| AMEX60DD054679 | LOC108790595[nr] |
| AMEX60DD016981 | HNRNPK |
| AMEX60DD051124 | AMEX60DD051124 |
| AMEX60DD023569 | EDEM1 |
| AMEX60DD044149 | UGCG[hs] |
| AMEX60DD006421 | LYPA_23C014284[nr]\|PKP2[hs] |
| AMEX60DD020891 | DV515_00014021[nr]\|PRKCB[hs] |
| AMEX60DD048139 | TUBGCP3 |
| AMEX60DD007108 | LOC115460526[nr]\|ACAN[hs] |
| AMEX60DD018446 | METTL11B |
| AMEX60DD003229 | AMEX60DD003229 |
| AMEX60DD043561 | TMEM150C |
| AMEX60DD003204 | AMEX60DD003204 |
| AMEX60DD051009 | LOC115097266[nr] |
| AMEX60DD028939 | CDKN2AIPNL.S[nr]\|CDKN2AIPNL[hs] |
| AMEX60DD022433 | DGKB[hs] |
| AMEX60DDU001009500 | DHTKD1 |
| AMEX60DD009892 | RUNDC3A |
| AMEX60DD010276 | ARL5C[nr]\|ARL5B[hs] |
| AMEX60DD045012 | EDNRA |
| AMEX60DD055590 | RBM45 |
| AMEX60DD009811 | IFI35 |
| AMEX60DD016273 | LOC100497714[nr]\|KCNC1[hs] |
| AMEX60DD009667 | LOC115481964[nr]\|HEG1[hs] |

| | |
| --- | --- |
| AMEX60DD039714 | RGS20[nr] |
| AMEX60DD033199 | TRIB2 |
| AMEX60DD038323 | MDH1 |
| AMEX60DD015571 | NUTF2 |
| AMEX60DD010714 | VARS1[nr]\|VARS[hs] |
| AMEX60DD026866 | CHD4 |
| AMEX60DD050542 | OLFML2A |
| AMEX60DD000122 | PUS1 |
| AMEX60DD033060 | AMEX60DD033060 |
| AMEX60DD042595 | AMEX60DD042595 |
| AMEX60DDU001005434 | AMEX60DDU001005434 |
| AMEX60DD028585 | MAP1LC3A |
| AMEX60DD035850 | CNRIP1 |
| AMEX60DDU001007313 | D4764_15G0009230[nr] |
| AMEX60DD031724 | LOC115080141[nr]\|ADGRE5[hs] |
| AMEX60DD015057 | LOC108925224[nr]\|TPM3[hs] |
| AMEX60DD055289 | TRA2B |
| AMEX60DDU001041068 | AMEX60DDU001041068 |
| AMEX60DD017361 | DPX16_12726[nr] |
| AMEX60DD026836 | AMEX60DD026836 |
| AMEX60DD046109 | REEP1 |
| AMEX60DD017284 | TTYH1 |
| AMEX60DD021882 | GPR158 |
| AMEX60DD029890 | ORMDL2 |
| AMEX60DD040935 | ZNF432[nr]\|ZNF268[hs] |
| AMEX60DD037248 | SLC25A5 |
| AMEX60DDU001010347 | AMEX60DDU001010347 |
| AMEX60DD029685 | CERS5[hs] |
| AMEX60DDU001007110 | AMEX60DDU001007110 |
| AMEX60DD052644 | LOC108387747[nr]\|BTAF1[hs] |
| AMEX60DD038224 | COBL |
| AMEX60DD028587 | ROHU_011646[nr]\|TP53INP2[hs] |
| AMEX60DD054808 | BLMH |
| AMEX60DD011947 | LOC101939406[nr]\|TMEM151B[hs] |
| AMEX60DD021233 | MAFK[hs] |
| AMEX60DD028950 | RPS16 |
| AMEX60DD022856 | DR999_PMT13590[nr]\|SPRY3[hs] |
| AMEX60DD010782 | SYNGAP1 |
| AMEX60DDU001030221 | AMEX60DDU001030221 |
| AMEX60DDU001002814 | HMCES |
| AMEX60DD007972 | TNPO3 |
| AMEX60DD032963 | DR999_PMT08470[nr]\|TNFRSF21[hs] |
| AMEX60DD004295 | PTPN5 |
| AMEX60DD007283 | ROHU_010226[nr] |
| AMEX60DD015557 | GLG1 |

| | |
| --- | --- |
| AMEX60DD050866 | LOC101945368[nr]\|TESK1[hs] |
| AMEX60DDU001032534 | AMEX60DDU001032534 |
| AMEX60DD029362 | LGALS1[hs] |
| AMEX60DD055682 | RAPGEF4 |
| AMEX60DD005352 | ANXA2 |
| AMEX60DD028446 | SNTA1 |
| AMEX60DD036349 | KIF6 |
| AMEX60DDU001031962 | AMEX60DDU001031962 |
| AMEX60DDU001016515 | AMEX60DDU001016515 |
| AMEX60DD047334 | HUNK |
| AMEX60DD038931 | CHMP5 |
| AMEX60DD004961 | FIBIN |
| AMEX60DD025393 | CUNH11ORF98[nr]\|C11ORF98[hs] |
| AMEX60DD047638 | MED14 |
| AMEX60DDU001015249 | IP6K3[nr] |
| AMEX60DDU001002119 | LOC112547415[nr] |
| AMEX60DD015562 | ENKD1 |
| AMEX60DD006430 | TTLL12 |
| AMEX60DD039264 | PTPRM |
| AMEX60DD043850 | FRMPD1 |
| AMEX60DD038336 | LOC101388585[nr]\|EEF1E1[hs] |
| AMEX60DD037928 | LOC100130764[hs] |
| AMEX60DD005100 | EHF |
| AMEX60DD052601 | TBC1D12 |
| AMEX60DD040162 | SDC2 |
| AMEX60DD047290 | DNAJC28 |
| AMEX60DD056143 | MRAS |
| AMEX60DD005533 | YTHDF2 |
| AMEX60DD052965 | DUI87_11563[nr]\|ACTR1A[hs] |
| AMEX60DDU001036002 | AMEX60DDU001036002 |
| AMEX60DD020885 | ARHGAP17 |
| AMEX60DD010865 | MR1[hs] |
| AMEX60DD038976 | EPB41L4B |
| AMEX60DD000167 | RANBP1.L[nr]\|RANBP1[hs] |
| AMEX60DD012612 | LOC115077921[nr]\|MOSPD1[hs] |
| AMEX60DD046338 | UBQLN1 |
| AMEX60DDU001016865 | LOC115647286[nr]\|ZMYM5[hs] |
| AMEX60DD008373 | TDG |
| AMEX60DD007694 | AMEX60DD007694 |
| AMEX60DDU001011736 | LOC106732414[nr] |
| AMEX60DD037430 | AMEX60DD037430 |
| AMEX60DD043501 | GSR |
| AMEX60DD009439 | ABHD4.S[nr]\|ABHD4[hs] |
| AMEX60DD031935 | MAST1 |
| AMEX60DDU001012389 | AMEX60DDU001012389 |

| | |
| --- | --- |
| AMEX60DD050514 | AMEX60DD050514 |
| AMEX60DD022069 | ZDHHC3 |
| AMEX60DD025769 | PTCD1 |
| AMEX60DDU001025853 | AMEX60DDU001025853 |
| AMEX60DD023582 | ITPR1 |
| AMEX60DD027147 | FAM110A[nr]\|FAM110B[hs] |
| AMEX60DDU001037013 | LRRC8B |
| AMEX60DDU001017538 | NLK |
| AMEX60DD019649 | RNF11.L[nr]\|RNF11[hs] |
| AMEX60DD045241 | PALLD |
| AMEX60DD029536 | TARBP2 |
| AMEX60DD022500 | PHF14 |
| AMEX60DD005617 | TMEM222 |
| AMEX60DD016752 | PARPI_0016059[nr] |
| AMEX60DD039693 | AMEX60DD039693 |
| AMEX60DD030529 | AB205_0056310[nr]\|SBK1[hs] |
| AMEX60DD020082 | LOC107385082[nr] |
| AMEX60DD056612 | LOC114789635[nr]\|ZNF420[hs] |
| AMEX60DD045514 | EXOC1L |
| AMEX60DD052836 | AVPI1 |
| AMEX60DD021682 | GTPBP4 |
| AMEX60DD024737 | PTGIR |
| AMEX60DD006300 | IFRD1 |
| AMEX60DDU001027252 | AMEX60DDU001027252 |
| AMEX60DD031989 | ELOF1 |
| AMEX60DD027078 | AMEX60DD027078 |
| AMEX60DD049619 | NOX4 |
| AMEX60DD050754 | RABGAP1 |
| AMEX60DD035611 | AB205_0183950[nr]\|RAB1A[hs] |
| AMEX60DD005778 | CLIC4 |
| AMEX60DD016986 | HNRNPK |
| AMEX60DD021369 | CSRNP1[nr]\|CSRNP3[hs] |
| AMEX60DD055295 | DNAJB11 |
| AMEX60DDU001000457 | AMEX60DDU001000457 |
| AMEX60DD045222 | KLHL2 |
| AMEX60DD029609 | METTL1 |
| AMEX60DD007349 | RTN4RL2 |
| AMEX60DD004094 | ADAM10 |
| AMEX60DD003891 | AMEX60DD003891 |
| AMEX60DDU001015469 | LOC113745982[nr] |
| AMEX60DD026578 | U2AF1 |
| AMEX60DD022217 | AKAP9[nr] |
| AMEX60DD028710 | LOC115097283[nr]\|CMKLR1[hs] |
| AMEX60DDU001022591 | AMEX60DDU001022591 |
| AMEX60DD040334 | EOD39_8286[nr]\|PRDM11[hs] |

| | |
| --- | --- |
| AMEX60DD020454 | LOC101931165[nr]\|NOMO1[hs] |
| AMEX60DD041348 | LOC112122692[nr]\|TMEM8B[hs] |
| AMEX60DD035060 | EIF4A3 |
| AMEX60DD024769 | AB205_0155900[nr]\|TRAPPC6B[hs] |
| AMEX60DD055620 | ATF2 |
| AMEX60DD032912 | AMEX60DD032912 |
| AMEX60DD019958 | AMEX60DD019958 |
| AMEX60DDU001034208 | AMEX60DDU001034208 |
| AMEX60DDU001011217 | AMEX60DDU001011217 |
| AMEX60DD051549 | MRTO4[nr] |
| AMEX60DDU001009504 | DHTKD1 |
| AMEX60DD052518 | STAMBPL1 |
| AMEX60DD006106 | YARS1 |
| AMEX60DD015438 | AMEX60DD015438 |
| AMEX60DD052051 | RANGAP1 |
| AMEX60DD010841 | HLAA[hs] |
| AMEX60DD036785 | LOC108803445[nr]\|RHOG[hs] |
| AMEX60DDU001040577 | AMEX60DDU001040577 |
| AMEX60DD012853 | LOC102367331[nr]\|IRS1[hs] |
| AMEX60DD056621 | GALNT5[nr] |
| AMEX60DD022462 | TSPAN13 |
| AMEX60DD032424 | FQN60_006510[nr] |
| AMEX60DD007445 | PUS7 |
| AMEX60DD007129 | LOC115659439[nr] |
| AMEX60DD046068 | UVSSA |
| AMEX60DD051153 | CASZ1 |
| AMEX60DD027007 | STIP1 |
| AMEX60DD021292 | LOC113041881[nr]\|GARS1[hs] |
| AMEX60DD020616 | LOC115099612[nr]\|RTP3[hs] |
| AMEX60DD047849 | TBC1D8 |
| AMEX60DD011391 | AMEX60DD011391 |
| AMEX60DD051938 | AMEX60DD051938 |
| AMEX60DDU001005791 | SSH1 |
| AMEX60DD019227 | RNPC3 |
| AMEX60DD003332 | CIB1 |
| AMEX60DDU001003555 | AMEX60DDU001003555 |
| AMEX60DDU001010049 | AMEX60DDU001010049 |
| AMEX60DDU001003553 | AMEX60DDU001003553 |
| AMEX60DD033580 | DR999_PMT03998[nr]\|OGFRL1[hs] |
| AMEX60DD015228 | ATMIN |
| AMEX60DDU001012624 | LOC115207110[nr] |
| AMEX60DD020077 | FAM183A |
| AMEX60DD012005 | MTA1 |
| AMEX60DDU001030934 | DPX16_12726[nr] |
| AMEX60DD009440 | DAD1 |

| | |
| --- | --- |
| AMEX60DDU001003151 | LOC113406115[nr]\|WASF3[hs] |
| AMEX60DD054223 | HIP1 |
| AMEX60DDU001037288 | LOC101952591[nr] |
| AMEX60DD031504 | RFNG |
| AMEX60DD010771 | AMEX60DD010771 |
| AMEX60DD048545 | TBL1X |
| AMEX60DD003295 | AMEX60DD003295 |
| AMEX60DDU001032693 | AMEX60DDU001032693 |
| AMEX60DD002515 | AMEX60DD002515 |
| AMEX60DD030730 | AMEX60DD030730 |
| AMEX60DD000652 | P2RX4 |
| AMEX60DD034027 | MCHR2 |
| AMEX60DD030092 | G3BP1 |
| AMEX60DDU001033548 | AMEX60DDU001033548 |
| AMEX60DD051270 | CCNL2 |
| AMEX60DD041789 | PARPI_0016506[nr]\|RAB27B[hs] |
| AMEX60DD040462 | MTSS1 |
| AMEX60DD031298 | GPRC5C |
| AMEX60DD021362 | GORASP1 |
| AMEX60DD003794 | SEC11A |
| AMEX60DD050268 | LOC109730389[nr] |
| AMEX60DD032601 | EMILIN1 |
| AMEX60DD022429 | LOC106801961[nr]\|DGKB[hs] |
| AMEX60DDU001008654 | AMEX60DDU001008654 |
| AMEX60DDU001009581 | E1301_TTI003913[nr] |
| AMEX60DD043168 | GDA |
| AMEX60DDU001019198 | VWA8[nr] |
| AMEX60DD021253 | DCUN1D3 |
| AMEX60DD004104 | OTUD7A |
| AMEX60DD008881 | LOC107106814[nr]\|CYP2F1[hs] |
| AMEX60DD011935 | EHD4.L[nr]\|EHD4[hs] |
| AMEX60DD015461 | CEBPZ |
| AMEX60DD045500 | PPAT |
| AMEX60DDU001017596 | AMEX60DDU001017596 |
| AMEX60DD018160 | LOC102367138[nr]\|DDX6[hs] |
| AMEX60DD007384 | LOC115456763[nr] |
| AMEX60DD043188 | ANXA1.2.S[nr]\|ANXA1[hs] |
| AMEX60DD045606 | AMEX60DD045606 |
| AMEX60DD055383 | AMEX60DD055383 |
| AMEX60DD004324 | CPT1A[hs] |
| AMEX60DD006563 | AMEX60DD006563 |
| AMEX60DD051535 | OTUD3 |
| AMEX60DDU001012547 | XELAEV_18000510MG[nr] |
| AMEX60DD012016 | LOC115090131[nr]\|RDH12[hs] |
| AMEX60DD023386 | SEC61A1 |

| | |
| --- | --- |
| AMEX60DD015833 | OSGIN1 |
| AMEX60DD052622 | LOC104468509[nr]\|PDE6C[hs] |
| AMEX60DD036250 | CDC42BPA |
| AMEX60DD036308 | CLIP4 |
| AMEX60DD027970 | AMEX60DD027970 |
| AMEX60DD018073 | CIC |
| AMEX60DD010224 | KPNB1 |
| AMEX60DD041982 | OXCT1 |
| AMEX60DD010226 | NPEPPS |
| AMEX60DD009733 | AMEX60DD009733 |
| AMEX60DD039175 | UBXN2B |
| AMEX60DD045577 | FRYL |
| AMEX60DD032709 | PARPI_0008565[nr]\|SCARA3[hs] |
| AMEX60DD025273 | LOC101940869[nr]\|RBM4[hs] |
| AMEX60DD044393 | AMEX60DD044393 |
| AMEX60DD034184 | KPNA5 |
| AMEX60DD030712 | LOC112547415[nr] |
| AMEX60DDU001042116 | AMEX60DDU001042116 |
| AMEX60DD037589 | TENT5D[nr]\|TENT5C[hs] |
| AMEX60DD055744 | SCN2A[hs] |
| AMEX60DD053752 | AMEX60DD053752 |
| AMEX60DDU001021685 | AMEX60DDU001021685 |
| AMEX60DD054061 | C1QBP[nr] |
| AMEX60DD050957 | NSMF |
| AMEX60DD031284 | TTYH2[hs] |
| AMEX60DDU001004015 | AMEX60DDU001004015 |
| AMEX60DD012892 | AMEX60DD012892 |
| AMEX60DD035014 | CDK19[hs] |
| AMEX60DD035015 | CDK19[hs] |
| AMEX60DDU001016284 | LOC108718530[nr] |
| AMEX60DDU001007228 | AMEX60DDU001007228 |
| AMEX60DD006653 | PTPRO |
| AMEX60DD015255 | AMEX60DD015255 |
| AMEX60DD054989 | NOP58 |
| AMEX60DD001692 | PARPI_0014716[nr] |
| AMEX60DDU001035093 | AMEX60DDU001035093 |
| AMEX60DD051328 | SKI |
| AMEX60DD037783 | SLC25A53 |
| AMEX60DD013803 | NCLN |
| AMEX60DD050531 | LOC115396492[nr] |
| AMEX60DDU001005068 | AMEX60DDU001005068 |
| AMEX60DDU001035030 | AMEX60DDU001035030 |
| AMEX60DD042306 | HOMER1 |
| AMEX60DD007337 | FAM216B |
| AMEX60DD024588 | CUNH19ORF47[nr]\|C19ORF47[hs] |

| | |
|---|---|
| AMEX60DD031684 | LOC103167973[nr]\|CLEC4G[hs] |
| AMEX60DD053242 | KCNK18 |
| AMEX60DD000968 | ZMAT5 |
| AMEX60DD009591 | LOC115457583[nr] |
| AMEX60DD011305 | ATXN3 |
| AMEX60DD022861 | DKC1 |
| AMEX60DD053275 | PLPP4 |
| AMEX60DDU001005671 | AMEX60DDU001005671 |
| AMEX60DD030954 | AMEX60DD030954 |
| AMEX60DDU001015120 | AMEX60DDU001015120 |
| AMEX60DD020706 | AMEX60DD020706 |
| AMEX60DD027748 | ARHGEF37 |
| AMEX60DD050226 | SLC25A25 |
| AMEX60DD007780 | TBC1D15 |
| AMEX60DD002603 | PLEKHA2 |
| AMEX60DDU001026779 | AMEX60DDU001026779 |
| AMEX60DD038012 | KBTBD2 |
| AMEX60DD033027 | FKBP1B |
| AMEX60DDU001039752 | AMEX60DDU001039752 |
| AMEX60DD028683 | SRC |
| AMEX60DDU001032014 | AMEX60DDU001032014 |
| AMEX60DDU001002068 | LOC106702273[nr]\|ENV[hs] |
| AMEX60DD015757 | CFAP45.L[nr]\|CFAP45[hs] |
| AMEX60DD019794 | AMEX60DD019794 |
| AMEX60DD028147 | LOC108798012[nr] |
| AMEX60DD054014 | ROBO2[hs] |
| AMEX60DDU001012302 | LOC106702273[nr]\|ENV[hs] |
| AMEX60DD012863 | SAP25[nr] |
| AMEX60DD018730 | C6H1ORF53[nr]\|C1ORF53[hs] |
| AMEX60DD053510 | B3GAT1 |
| AMEX60DD034440 | AMEX60DD034440 |
| AMEX60DDU001024180 | AMEX60DDU001024180 |
| AMEX60DDU001017396 | AMEX60DDU001017396 |
| AMEX60DDU001015949 | AMEX60DDU001015949 |
| AMEX60DD055353 | UBE2G2[nr] |
| AMEX60DD028778 | STK32A |
| AMEX60DD020911 | RAS-DVA1.L[nr]\|RASD2[hs] |
| AMEX60DD031036 | LOC115090966[nr]\|TRIM25[hs] |
| AMEX60DD015225 | LOC115095001[nr]\|PPP1R3D[hs] |
| AMEX60DD050189 | LOC114803388[nr]\|ZNF624[hs] |
| AMEX60DDU001034974 | AMEX60DDU001034974 |
| AMEX60DD054353 | LOC106702022[nr] |
| AMEX60DD006907 | WNK1 |
| AMEX60DD023898 | TAFA1[hs] |
| AMEX60DD018605 | NPL |

| | |
|---|---|
| AMEX60DD009589 | PPP1R3E |
| AMEX60DD004417 | AMEX60DD004417 |
| AMEX60DDU001000480 | AMEX60DDU001000480 |
| AMEX60DD045767 | DHX15 |
| AMEX60DD039171 | AMEX60DD039171 |
| AMEX60DD045618 | ATP8A1 |
| AMEX60DDU001025134 | AMEX60DDU001025134 |
| AMEX60DD017452 | HSPBP1 |
| AMEX60DD051553 | AMEX60DD051553 |
| AMEX60DD030618 | AMEX60DD030618 |
| AMEX60DD007808 | AMEX60DD007808 |
| AMEX60DD009547 | LOC112846876[nr] |
| AMEX60DDU001029368 | AMEX60DDU001029368 |
| AMEX60DDU001004012 | AMEX60DDU001004012 |
| AMEX60DD025653 | KCND1 |
| AMEX60DD039477 | ABHD3 |
| AMEX60DD051259 | CPTP[nr] |
| AMEX60DD024244 | MST1[nr] |
| AMEX60DD053513 | ACAD8 |
| AMEX60DD056208 | XRCC5 |
| AMEX60DDU001017772 | AMEX60DDU001017772 |
| AMEX60DD045483 | SGCZ |
| AMEX60DD003901 | ISLR2 |
| AMEX60DD038000 | AV530_008533[nr]\|PDE1C[hs] |
| AMEX60DDU001007511 | LOC114150198[nr] |
| AMEX60DD047137 | AMEX60DD047137 |
| AMEX60DD044962 | SMARCA5 |
| AMEX60DDU001016395 | AMEX60DDU001016395 |
| AMEX60DDU001034415 | AMEX60DDU001034415 |
| AMEX60DD042046 | HCN1 |
| AMEX60DD020561 | AMEX60DD020561 |
| AMEX60DD012063 | RAB15 |
| AMEX60DD031257 | COG1 |
| AMEX60DDU001003752 | AMEX60DDU001003752 |
| AMEX60DDU001038739 | AMEX60DDU001038739 |
| AMEX60DD028039 | MMP25 |
| AMEX60DD039118 | EPB41L3 |
| AMEX60DDU001017324 | LOC108785065[nr] |
| AMEX60DD010858 | HLA-DPB1[hs] |
| AMEX60DD010993 | PPP2R5E.L[nr]\|PPP2R5E[hs] |
| AMEX60DD033501 | BEND6 |
| AMEX60DD035286 | DESI2 |
| AMEX60DD054197 | TAF1D |
| AMEX60DD016980 | HNRNPK |
| AMEX60DD048480 | MBTPS2 |

| | |
|---|---|
| AMEX60DDU001026742 | AMEX60DDU001026742 |
| AMEX60DDU001013165 | AMEX60DDU001013165 |
| AMEX60DD022852 | LOC101942098[nr]\|POU4F2[hs] |
| AMEX60DDU001015071 | AMEX60DDU001015071 |
| AMEX60DDU001036110 | AMEX60DDU001036110 |
| AMEX60DD040399 | DEPTOR |
| AMEX60DD027436 | AMEX60DD027436 |
| AMEX60DD028331 | AMEX60DD028331 |
| AMEX60DD013172 | AMEX60DD013172 |
| AMEX60DD008585 | SARS1[nr] |
| AMEX60DD003751 | MYEF2 |
| AMEX60DD022359 | SEM1 |
| AMEX60DD043825 | DR999_PMT21080[nr]\|TDRD7[hs] |
| AMEX60DDU001017482 | AMEX60DDU001017482 |
| AMEX60DD009573 | FITM1 |
| AMEX60DD022498 | AMEX60DD022498 |
| AMEX60DD031784 | ATP13A1 |
| AMEX60DDU001024594 | AMEX60DDU001024594 |
| AMEX60DD055368 | MAP2 |
| AMEX60DD010091 | AMEX60DD010091 |
| AMEX60DDU001015633 | AMEX60DDU001015633 |
| AMEX60DD033737 | AMEX60DD033737 |
| AMEX60DD026809 | USP5[nr] |
| AMEX60DDU001020337 | AMEX60DDU001020337 |
| AMEX60DD048993 | LOC112547415[nr] |
| AMEX60DDU001011124 | AMEX60DDU001011124 |
| AMEX60DDU001009775 | ACTR3 |
| AMEX60DD054833 | DHRS13 |
| AMEX60DD008291 | SCAF11 |
| AMEX60DD007773 | OSBPL8 |
| AMEX60DD050070 | AMEX60DD050070 |
| AMEX60DD020326 | ANKS3 |
| AMEX60DD010595 | ORF2[nr] |
| AMEX60DD009683 | LOC102940568[nr]\|ASIC2[hs] |
| AMEX60DD006501 | BICD1 |
| AMEX60DD019086 | LRRC8C |
| AMEX60DD050621 | LOC112111314[nr]\|CUTA[hs] |
| AMEX60DD017476 | DNAJC1 |
| AMEX60DD030282 | APBB3[nr] |
| AMEX60DD050917 | AJM1[nr]\|PHPT1[hs] |
| AMEX60DD013365 | LOC106702273[nr] |
| AMEX60DD020801 | LOC101945813[nr] |
| AMEX60DD011974 | LOC115650149[nr]\|ACOT6[hs] |
| AMEX60DD001800 | SPTSSB |
| AMEX60DD030170 | SQSTM1[nr]\|OSIL[hs] |

| | |
| --- | --- |
| AMEX60DD010090 | EIF1 |
| AMEX60DD026037 | LOC115460032[nr]\|CNBD2[hs] |
| AMEX60DD040840 | AMEX60DD040840 |
| AMEX60DD052843 | UBTD1 |
| AMEX60DD040096 | RUNX1T1 |
| AMEX60DD002065 | DIPK2A |
| AMEX60DD001381 | LOC115468086[nr]\|RETSAT[hs] |
| AMEX60DD008761 | UHRF1BP1 |
| AMEX60DDU001022751 | AMEX60DDU001022751 |
| AMEX60DD023347 | CELSR3 |
| AMEX60DD035182 | MEMO1 |
| AMEX60DD010863 | LOC112123664[nr] |
| AMEX60DD022720 | TCAIM |
| AMEX60DDU001022960 | AMEX60DDU001022960 |
| AMEX60DD010687 | LOC115080956[nr] |
| AMEX60DD050264 | PTRH1 |
| AMEX60DD049226 | AMEX60DD049226 |
| AMEX60DD054054 | CAMKK1 |
| AMEX60DD035199 | AMEX60DD035199 |
| AMEX60DDU001023577 | AMEX60DDU001023577 |
| AMEX60DD047583 | UBA52 |
| AMEX60DD035736 | PLCB1 |
| AMEX60DD043445 | ERMP1 |
| AMEX60DDU001006143 | AMEX60DDU001006143 |
| AMEX60DDU001008480 | AMEX60DDU001008480 |
| AMEX60DD052774 | DR999_PMT16499[nr]\|ENTPD1[hs] |
| AMEX60DD027655 | KCNS1 |
| AMEX60DDU001002156 | PCYT1B |
| AMEX60DD044755 | PCDH10 |
| AMEX60DD031307 | NPLOC4 |
| AMEX60DDU001007542 | AP2B1 |
| AMEX60DDU001031621 | AMEX60DDU001031621 |
| AMEX60DD010256 | D4764_06G0009800[nr]\|PSMB3[hs] |
| AMEX60DD053801 | TBCEL |
| AMEX60DD028114 | AMEX60DD028114 |
| AMEX60DD020612 | GDE1 |
| AMEX60DD026272 | LOC107301121[nr]\|ZNF418[hs] |
| AMEX60DD004304 | CARS1 |
| AMEX60DD016335 | RUVBL2 |
| AMEX60DD017078 | CPNE7 |
| AMEX60DDU001019045 | LOC112975582[nr]\|MTMR9[hs] |
| AMEX60DD003017 | PSMD1 |
| AMEX60DDU001024822 | AMEX60DDU001024822 |
| AMEX60DD001632 | TTC14 |
| AMEX60DD037479 | PHF6 |

| | |
|---|---|
| AMEX60DDU001027537 | AKAP6 |
| AMEX60DD035638 | UGP2 |
| AMEX60DD038483 | ID4 |
| AMEX60DD014041 | MYO9B |
| AMEX60DDU001040201 | AMEX60DDU001040201 |
| AMEX60DD001552 | EPHB3 |
| AMEX60DD032374 | AMEX60DD032374 |
| AMEX60DD007497 | LOC104542801[nr]\|SLC2A13[hs] |
| AMEX60DD006564 | TSPAN9 |
| AMEX60DDU001022395 | AMEX60DDU001022395 |
| AMEX60DD055664 | DYNC1I2 |
| AMEX60DD049224 | STARD13 |
| AMEX60DD024076 | BAP1 |
| AMEX60DD031664 | AKAP8L |
| AMEX60DD029186 | SNU13 |
| AMEX60DD053587 | AMEX60DD053587 |
| AMEX60DD035545 | AMEX60DD035545 |
| AMEX60DD030995 | CA10 |
| AMEX60DD008617 | NAV1 |
| AMEX60DD040246 | BAALC |
| AMEX60DD033052 | AMEX60DD033052 |
| AMEX60DD016882 | LOC116043362[nr] |
| AMEX60DD028854 | CCNI2[nr]\|CCNI[hs] |
| AMEX60DD002742 | LOC115478817[nr]\|GPR35[hs] |
| AMEX60DD014280 | SHD |
| AMEX60DD012134 | LOC115393054[nr]\|LOC105373926[hs] |
| AMEX60DD043680 | NUP54 |
| AMEX60DDU001009843 | M1AP[nr] |
| AMEX60DD045582 | LOC115083978[nr]\|FNDC9[hs] |
| AMEX60DDU001004729 | AMEX60DDU001004729 |
| AMEX60DDU001018495 | AMEX60DDU001018495 |
| AMEX60DDU001025213 | AMEX60DDU001025213 |
| AMEX60DD047833 | CHST10 |
| AMEX60DD052816 | CRTAC1 |
| AMEX60DD011456 | AREL1 |
| AMEX60DDU001040896 | AMEX60DDU001040896 |
| AMEX60DD022013 | AMEX60DD022013 |
| AMEX60DD026571 | LOC102378593[nr]\|CLEC2D[hs] |
| AMEX60DD009049 | KLHDC8A |
| AMEX60DD051292 | LOC115076734[nr]\|ATAD3A[hs] |
| AMEX60DDU001041147 | AMEX60DDU001041147 |
| AMEX60DD047402 | LOC108698892[nr]\|ERV3-2[hs] |
| AMEX60DDU001012716 | AMEX60DDU001012716 |
| AMEX60DD050721 | AMEX60DD050721 |
| AMEX60DDU001003501 | RAMP3 |

| | |
| --- | --- |
| AMEX60DDU001007374 | AMEX60DDU001007374 |
| AMEX60DD024625 | HHIPL1L.L[nr]\|HHIPL1[hs] |
| AMEX60DD003030 | NCL |
| AMEX60DD006901 | CCDC77 |
| AMEX60DD003081 | RUBCN |
| AMEX60DD054625 | TBX2 |
| AMEX60DD019499 | LOC101397869[nr]\|PLPP3[hs] |
| AMEX60DD027905 | NHP2 |
| AMEX60DD027495 | UBE2C |
| AMEX60DD038501 | COI[nr]\|MT-CO1[hs] |
| AMEX60DD014043 | LOC104465088[nr] |
| AMEX60DD023122 | AMEX60DD023122 |
| AMEX60DD028241 | FUS[nr] |
| AMEX60DD002625 | AMEX60DD002625 |
| AMEX60DD008393 | AMEX60DD008393 |
| AMEX60DD019642 | LOC102684739[nr]\|CALR[hs] |
| AMEX60DD045807 | LOC102937294[nr]\|FAM184B[hs] |
| AMEX60DD015649 | RIPOR1 |
| AMEX60DD035178 | SYTL3 |
| AMEX60DDU001003748 | AMEX60DDU001003748 |
| AMEX60DD013080 | AMEX60DD013080 |
| AMEX60DD017581 | LOC115081182[nr]\|FUT2[hs] |
| AMEX60DD012607 | SPEN[nr] |
| AMEX60DD056077 | UMPS[nr] |
| AMEX60DD039111 | TMEM200C |
| AMEX60DDU001036360 | SLC26A11 |
| AMEX60DD047196 | LOC110071128[nr] |
| AMEX60DD011163 | IFT43 |
| AMEX60DDU001024486 | AMEX60DDU001024486 |
| AMEX60DDU001040538 | LOC109045189[nr] |
| AMEX60DD006093 | LOC113746826[nr] |
| AMEX60DD050970 | PARPI_0015912[nr]\|ZMYND19[hs] |
| AMEX60DD027094 | AB205_0028190[nr]\|PRPF6[hs] |
| AMEX60DD034947 | PDE10A |
| AMEX60DD004302 | OSBPL5 |
| AMEX60DD049195 | SERTM1 |
| AMEX60DDU001039410 | AMEX60DDU001039410 |
| AMEX60DD025887 | TMEM130 |
| AMEX60DD054940 | PITPNA |
| AMEX60DDU001030140 | AMEX60DDU001030140 |
| AMEX60DD035642 | AMEX60DD035642 |
| AMEX60DDU001017646 | AMEX60DDU001017646 |
| AMEX60DD047441 | AMEX60DD047441 |
| AMEX60DD010387 | PPP1R11 |
| AMEX60DD047297 | IL10RB |

| | |
| --- | --- |
| AMEX60DD042913 | PRRC1 |
| AMEX60DD013409 | AMEX60DD013409 |
| AMEX60DDU001022880 | AMEX60DDU001022880 |
| AMEX60DD021276 | DLEC1 |
| AMEX60DD005863 | GNL2 |
| AMEX60DD034791 | FUCA2 |
| AMEX60DD045809 | MED28 |
| AMEX60DD010718 | LOC103280993[nr]\|SAPCD2[hs] |
| AMEX60DDU001029831 | LOC115460466[nr] |
| AMEX60DD030482 | SHISA8[nr] |
| AMEX60DD004062 | CRABP1 |
| AMEX60DDU001004802 | LOC104277869[nr]\|PTPRT[hs] |
| AMEX60DD041727 | SMAD7 |
| AMEX60DD031899 | ICAM5[nr] |
| AMEX60DDU001002822 | NTNG1[nr] |
| AMEX60DD007296 | GRK2 |
| AMEX60DD017546 | LOC114552212[nr] |
| AMEX60DD027426 | BCAS4 |
| AMEX60DD006606 | KCNA6.L[nr]\|KCNA3[hs] |
| AMEX60DD053252 | PARPI_0014716[nr] |
| AMEX60DDU001017246 | SH2B2 |
| AMEX60DDU001032368 | AMEX60DDU001032368 |
| AMEX60DDU001029654 | AMEX60DDU001029654 |
| AMEX60DD039488 | MIB1 |
| AMEX60DD024084 | SEMA3G |
| AMEX60DD006659 | DERA |
| AMEX60DD032118 | LOC100557872[nr]\|SLC25A23[hs] |
| AMEX60DD030621 | METRNL |
| AMEX60DD031117 | LOC104482854[nr]\|LOC348241[hs] |
| AMEX60DD015072 | ATP8B2 |
| AMEX60DD030445 | RBFOX2 |
| AMEX60DD041016 | LOC111861057[nr]\|GIN1[hs] |
| AMEX60DD009272 | ADCY4[nr]\|ADCY2[hs] |
| AMEX60DD022718 | TRIM71 |
| AMEX60DDU001005904 | AMEX60DDU001005904 |
| AMEX60DD042660 | ST8SIA4 |
| AMEX60DD015384 | NAE1[nr] |
| AMEX60DDU001027732 | SUSD3[nr] |
| AMEX60DD025625 | AMEX60DD025625 |
| AMEX60DD039970 | LOC101342876[nr]\|STMN2[hs] |
| AMEX60DD045565 | LOC109927996[nr]\|USP46[hs] |
| AMEX60DD040536 | LRRC6 |
| AMEX60DD001708 | XELAEV_18000510MG[nr] |
| AMEX60DD025972 | NT5M[nr] |
| AMEX60DD030449 | MYH9[hs] |

| | |
|---|---|
| AMEX60DDU001038459 | LOC112842401[nr]\|ENV[hs] |
| AMEX60DDU001042082 | CIB84_006201[nr]\|SLC17A5[hs] |
| AMEX60DD023492 | TRH |
| AMEX60DD025098 | LOC115479721[nr] |
| AMEX60DDU001028963 | AMEX60DDU001028963 |
| AMEX60DDU001021400 | DRAXIN |
| AMEX60DDU001000985 | LOC115079518[nr]\|C11ORF96[hs] |
| AMEX60DD034523 | GALNT2 |
| AMEX60DD024340 | LOC115100522[nr]\|SOCS5[hs] |
| AMEX60DD038961 | CIB84_003021[nr]\|GALNT1[hs] |
| AMEX60DD027215 | LOC108784922[nr] |
| AMEX60DD023280 | AMEX60DD023280 |
| AMEX60DDU001000957 | AMEX60DDU001000957 |
| AMEX60DD027076 | SLC2A4RG[nr]\|ZNF704[hs] |
| AMEX60DD010974 | AMEX60DD010974 |
| AMEX60DD012604 | SPEN[nr] |
| AMEX60DD049608 | CHORDC1 |
| AMEX60DD038430 | AAES_115042[nr]\|JARID2[hs] |
| AMEX60DD011467 | NPC2 |
| AMEX60DD007954 | CCDC136 |
| AMEX60DD008919 | KCND3 |
| AMEX60DD004520 | AMEX60DD004520 |
| AMEX60DD038196 | PIEZO2 |
| AMEX60DD028025 | PELO |
| AMEX60DD006187 | FUCA1 |
| AMEX60DD029906 | COQ10A |
| AMEX60DD025093 | LOC115098276[nr]\|SLC8A1[hs] |
| AMEX60DD038298 | NRN1 |
| AMEX60DDU001021830 | AMEX60DDU001021830 |
| AMEX60DDU001034142 | DPX16_17940[nr] |
| AMEX60DD042610 | GLRX |
| AMEX60DD021812 | SVIL |
| AMEX60DD013472 | SGTA[nr] |
| AMEX60DD048111 | LOC115469120[nr]\|IL1R1[hs] |
| AMEX60DD004749 | LMO1 |
| AMEX60DD033795 | LOC106702273[nr] |
| AMEX60DD017737 | FTO |
| AMEX60DD007089 | SLC37A3 |
| AMEX60DDU001023346 | AMEX60DDU001023346 |
| AMEX60DD010976 | MRPS18B |
| AMEX60DD002096 | PLOD2 |
| AMEX60DD028734 | AMEX60DD028734 |
| AMEX60DDU001031046 | YWHAG |
| AMEX60DD006236 | PCLO[nr] |
| AMEX60DDU001038937 | RAB3GAP1[nr] |

| | |
|---|---|
| AMEX60DDU001002180 | AMEX60DDU001002180 |
| AMEX60DD008091 | IP6K3[nr] |
| AMEX60DD025102 | LOC114650411[nr]\|NFKBIE[hs] |
| AMEX60DD055913 | AMEX60DD055913 |
| AMEX60DDU001038625 | AMEX60DDU001038625 |
| AMEX60DD028292 | LOC102360898[nr] |
| AMEX60DD021896 | OTUD1[nr] |
| AMEX60DD036175 | SUSD4 |
| AMEX60DDU001023855 | LOC106702273[nr]\|ENV[hs] |
| AMEX60DD039422 | TGIF1.L[nr] |
| AMEX60DD010516 | LOC110078804[nr]\|ABO[hs] |
| AMEX60DD034074 | MTRES1 |
| AMEX60DDU001001907 | AMEX60DDU001001907 |
| AMEX60DD037516 | AMEX60DD037516 |
| AMEX60DD045597 | PARPI_0019934[nr]\|GABRA4[hs] |
| AMEX60DD044678 | AMEX60DD044678 |
| AMEX60DDU001032810 | AMEX60DDU001032810 |
| AMEX60DD031792 | LOC107374453[nr]\|MAS1[hs] |
| AMEX60DD011017 | ZBTB1 |
| AMEX60DDU001000966 | AMEX60DDU001000966 |
| AMEX60DD032550 | NRBP1 |
| AMEX60DD022215 | LOC115466052[nr]\|MTERF1[hs] |
| AMEX60DDU001019141 | AMEX60DDU001019141 |
| AMEX60DD009563 | RNF31 |
| AMEX60DD023528 | SRGAP3 |
| AMEX60DD023191 | RYBP |
| AMEX60DD019084 | LRRC8B.S[nr]\|LRRC8B[hs] |
| AMEX60DD043216 | AMEX60DD043216 |
| AMEX60DD050468 | SURF2[nr] |
| AMEX60DD046594 | MONAX_5E047778[nr]\|ZNF182[hs] |
| AMEX60DD050596 | LOC115097050[nr]\|NOS1AP[hs] |
| AMEX60DD024845 | EXOC3L2[nr] |
| AMEX60DD045671 | KLHL5 |
| AMEX60DD023174 | PPP4R2 |
| AMEX60DD038576 | RIPOR2 |
| AMEX60DD016336 | GYS1 |
| AMEX60DD045640 | APBB2 |
| AMEX60DDU001025329 | AMEX60DDU001025329 |
| AMEX60DD024155 | RBM15B |
| AMEX60DDU001010756 | DOP1A |
| AMEX60DD035168 | SYTL3 |
| AMEX60DD033242 | NOL10 |
| AMEX60DD031778 | LOC115080553[nr] |
| AMEX60DD010015 | TUBG1[nr] |
| AMEX60DD054999 | WDR12 |

| | |
| --- | --- |
| AMEX60DD023205 | PLXNB1 |
| AMEX60DD005548 | ASAP3 |
| AMEX60DDU001017055 | AMEX60DDU001017055 |
| AMEX60DD040004 | ZFAND1 |
| AMEX60DD020283 | PTX4 |
| AMEX60DD047139 | TMPRSS2 |
| AMEX60DD028770 | SFXN1 |
| AMEX60DD025626 | AMEX60DD025626 |
| AMEX60DD036783 | OGT |
| AMEX60DD000803 | YBX1[nr] |
| AMEX60DD005519 | FD754_003049[nr] |
| AMEX60DD026066 | SMARCC1 |
| AMEX60DD030463 | CEBPG |
| AMEX60DD011010 | ESR2 |
| AMEX60DDU001017841 | AMEX60DDU001017841 |
| AMEX60DDU001000012 | ROHU_037325[nr] |
| AMEX60DD011323 | EML1 |
| AMEX60DD004528 | AMEX60DD004528 |
| AMEX60DDU001024632 | AMEX60DDU001024632 |
| AMEX60DD050340 | ASB6 |
| AMEX60DD005162 | LRRC4C |
| AMEX60DD049012 | CAB39L.L[nr]\|CAB39L[hs] |
| AMEX60DD043149 | APBA1 |
| AMEX60DDU001030795 | AMEX60DDU001030795 |
| AMEX60DD040695 | PYCR3 |
| AMEX60DDU001035544 | D4764_04G0009950[nr] |
| AMEX60DD022149 | AMEX60DD022149 |
| AMEX60DD051307 | LOC109314259[nr] |
| AMEX60DDU001000850 | LOC108701777[nr]\|PIEZO2[hs] |
| AMEX60DDU001025837 | AMEX60DDU001025837 |
| AMEX60DDU001026444 | LOC106580705[nr] |
| AMEX60DD042810 | AMEX60DD042810 |
| AMEX60DDU001031160 | AMEX60DDU001031160 |
| AMEX60DD038995 | DNTS_004227[nr]\|TXNL4A[hs] |
| AMEX60DD012057 | FUT8 |
| AMEX60DD045307 | GLRA3 |
| AMEX60DD025378 | BSCL2 |
| AMEX60DD014093 | AMEX60DD014093 |
| AMEX60DD026620 | AMEX60DD026620 |
| AMEX60DD031726 | AMEX60DD031726 |
| AMEX60DD033994 | AMEX60DD033994 |
| AMEX60DD030566 | MAP2K4 |
| AMEX60DD055643 | METTL5[hs] |
| AMEX60DDU001039413 | LOC102462795[nr] |
| AMEX60DDU001016266 | AMEX60DDU001016266 |

| | |
|---|---|
| AMEX60DD007014 | SSBP1[nr] |
| AMEX60DDU001027942 | AMEX60DDU001027942 |
| AMEX60DD010432 | AMEX60DD010432 |
| AMEX60DD026192 | COX3 |
| AMEX60DDU001000903 | AMEX60DDU001000903 |
| AMEX60DD023658 | PRKCD |
| AMEX60DD040637 | ADGRB1 |
| AMEX60DD034139 | ROHU_007132[nr]\|RNASEH1[hs] |
| AMEX60DD048675 | LOC114595149[nr] |
| AMEX60DD024125 | CISH |
| AMEX60DD018205 | LOC112107360[nr]\|GPR52[hs] |
| AMEX60DD034209 | AMEX60DD034209 |
| AMEX60DDU001030149 | LOC115088534[nr]\|HARBI1[hs] |
| AMEX60DDU001018039 | AMEX60DDU001018039 |
| AMEX60DDU001007372 | AMEX60DDU001007372 |
| AMEX60DD021960 | HIBADH |
| AMEX60DD004011 | LOC115930807[nr] |
| AMEX60DD030286 | PTTG1 |
| AMEX60DDU001031019 | AMEX60DDU001031019 |
| AMEX60DD000218 | MAPK1[nr] |
| AMEX60DD006261 | A6R68_11525[nr]\|GRM8[hs] |
| AMEX60DDU001011237 | AMEX60DDU001011237 |
| AMEX60DDU001038423 | AMEX60DDU001038423 |
| AMEX60DD050262 | LOC103184619[nr] |
| AMEX60DDU001032940 | LOC108797732[nr] |
| AMEX60DDU001040554 | AMEX60DDU001040554 |
| AMEX60DD042829 | TNFAIP8 |
| AMEX60DDU001026315 | AMEX60DDU001026315 |
| AMEX60DD005444 | SDC3 |
| AMEX60DD005180 | API5 |
| AMEX60DD019623 | AMEX60DD019623 |
| AMEX60DD002961 | AMEX60DD002961 |
| AMEX60DD009781 | AMEX60DD009781 |
| AMEX60DD016443 | LOC115466473[nr]\|ZNF524[hs] |
| AMEX60DD017394 | ATF5[nr] |
| AMEX60DD033672 | SH3BGRL2 |
| AMEX60DD011918 | AMEX60DD011918 |
| AMEX60DD001523 | FAM131A |
| AMEX60DD052126 | ERRFI1 |
| AMEX60DDU001020684 | LOC115479748[nr]\|CCN2[hs] |
| AMEX60DD018855 | MFSD14A |
| AMEX60DD049302 | AMEX60DD049302 |
| AMEX60DDU001009052 | LOC102461666[nr] |
| AMEX60DD050142 | AMEX60DD050142 |
| AMEX60DDU001008376 | LOC114595149[nr] |

| | |
|---|---|
| AMEX60DDU001030757 | AMEX60DDU001030757 |
| AMEX60DD000987 | THOC5 |
| AMEX60DD004090 | SLTM |
| AMEX60DD043757 | LOC115463736[nr]\|TRABD2A[hs] |
| AMEX60DD028954 | CUNH5ORF24[nr]\|C5ORF24[hs] |
| AMEX60DD046774 | TRAPPC10 |
| AMEX60DD016973 | IST1[nr] |
| AMEX60DDU001032598 | AMEX60DDU001032598 |
| AMEX60DD048109 | LOC115469120[nr]\|IL1R1[hs] |
| AMEX60DD025314 | AMEX60DD025314 |
| AMEX60DD027197 | AMEX60DD027197 |
| AMEX60DD043241 | AMEX60DD043241 |
| AMEX60DD020945 | LOC104135944[nr]\|HS3ST4[hs] |
| AMEX60DDU001009539 | AMEX60DDU001009539 |
| AMEX60DDU001022639 | LOC108698892[nr]\|TMEM161B[hs] |
| AMEX60DD037041 | ARHGEF9 |
| AMEX60DD033613 | CD109[nr] |
| AMEX60DD035177 | PARPI_0013755[nr]\|SYTL3[hs] |
| AMEX60DDU001032046 | AMEX60DDU001032046 |
| AMEX60DDU001016957 | AMEX60DDU001016957 |
| AMEX60DDU001026603 | RGS3 |
| AMEX60DD043946 | AMEX60DD043946 |
| AMEX60DDU001004986 | SUMO2 |
| AMEX60DD021300 | CRHR2 |
| AMEX60DDU001022292 | LOC104858050[nr] |
| AMEX60DD021031 | MBD1[nr] |
| AMEX60DD026323 | LOC108803450[nr]\|ZNF84[hs] |
| AMEX60DD014764 | PRUNE1 |
| AMEX60DDU001036280 | GLRX |
| AMEX60DD010895 | LOC100507703[hs] |
| AMEX60DD001487 | EIF2B5 |
| AMEX60DD046335 | DCTN1 |
| AMEX60DD052043 | PARPI_0009480[nr]\|ZNF362[hs] |
| AMEX60DD031166 | ROHU_007131[nr] |
| AMEX60DD032296 | AMEX60DD032296 |
| AMEX60DD004108 | GCNT3 |
| AMEX60DD012089 | DPF3 |
| AMEX60DD040895 | AMEX60DD040895 |
| AMEX60DD001792 | AMEX60DD001792 |
| AMEX60DD026860 | LOC115388170[nr]\|IFFO1[hs] |
| AMEX60DD008699 | LOC115459705[nr] |
| AMEX60DD047466 | USP25 |
| AMEX60DD011821 | ARF6 |
| AMEX60DD016210 | SYT3 |
| AMEX60DD025068 | ANAPL_03341[nr] |

| | |
|---|---|
| AMEX60DD041199 | ZNF432[nr]\|ZNF268[hs] |
| AMEX60DD020373 | TEDC2 |
| AMEX60DD039806 | GGH |
| AMEX60DD023650 | MUSTN1 |
| AMEX60DDU001019190 | SUGP2 |
| AMEX60DD033386 | ERICH1[nr] |
| AMEX60DD049858 | STARD10[nr] |
| AMEX60DDU001020418 | LOC115271584[nr] |
| AMEX60DDU001012914 | AMEX60DDU001012914 |
| AMEX60DD024439 | PARPI_0022992[nr]\|GJD2[hs] |
| AMEX60DD049432 | SLC35F2 |
| AMEX60DD051439 | KCNAB2 |
| AMEX60DD036693 | LOC116219103[nr] |
| AMEX60DD001382 | DUSP11 |
| AMEX60DD012202 | AKAP6 |
| AMEX60DD034339 | LOC115465822[nr]\|UTRN[hs] |
| AMEX60DD030159 | LOC113431048[nr] |
| AMEX60DD051417 | AMEX60DD051417 |
| AMEX60DD049725 | ACER3[nr] |
| AMEX60DDU001032026 | AMEX60DDU001032026 |
| AMEX60DD028488 | NFATC2IP |
| AMEX60DDU001040539 | DPX16_12726[nr] |
| AMEX60DD050984 | SLC31A1 |
| AMEX60DD011842 | HIF1A |
| AMEX60DDU001034690 | AMEX60DDU001034690 |
| AMEX60DD049488 | MMP13 |
| AMEX60DD026527 | LOC108803293[nr]\|ZKSCAN7[hs] |
| AMEX60DD010901 | AMEX60DD010901 |
| AMEX60DD006400 | CCH79_00014362[nr]\|PSMC2[hs] |
| AMEX60DDU001005235 | HIKESHI |
| AMEX60DDU001041252 | AMEX60DDU001041252 |
| AMEX60DD026189 | LOC115083441[nr] |
| AMEX60DD019048 | SH3GLB1 |
| AMEX60DDU001013361 | AMEX60DDU001013361 |
| AMEX60DD020017 | LOC115183147[nr] |
| AMEX60DDU001015703 | AMEX60DDU001015703 |
| AMEX60DD022841 | AMEX60DD022841 |
| AMEX60DD012015 | LOC108795758[nr]\|SRSF5[hs] |
| AMEX60DDU001007496 | AMEX60DDU001007496 |
| AMEX60DD012779 | LOC115457720[nr]\|PLSCR3[hs] |
| AMEX60DD036107 | ESRRG |
| AMEX60DD037648 | SRPX2 |
| AMEX60DD033728 | ME1 |
| AMEX60DD040542 | AMEX60DD040542 |
| AMEX60DD026813 | GPR162 |

| | |
|---|---|
| AMEX60DD008600 | LOC113407086[nr]\|CPNE8[hs] |
| AMEX60DDU001016750 | AMEX60DDU001016750 |
| AMEX60DD045255 | CLCN3 |
| AMEX60DD014980 | S10AB[nr]\|S100A11[hs] |
| AMEX60DD009323 | PSMB5 |
| AMEX60DD052871 | PPRC1 |
| AMEX60DDU001041681 | AB205_0111040[nr]\|CACNG5[hs] |
| AMEX60DD023325 | AMEX60DD023325 |
| AMEX60DD040950 | AMEX60DD040950 |
| AMEX60DDU001013679 | LOC106705230[nr] |
| AMEX60DD006802 | TULP3 |
| AMEX60DD021914 | OSBPL3 |
| AMEX60DD049315 | AMEX60DD049315 |
| AMEX60DD048933 | PCDH17 |
| AMEX60DDU001021592 | AMEX60DDU001021592 |
| AMEX60DD000846 | ASPHD2 |
| AMEX60DD055252 | HECW2 |
| AMEX60DD045225 | CPE |
| AMEX60DD037022 | DUI87_25150[nr] |
| AMEX60DD055140 | IDH1.S[nr]\|IDH1[hs] |
| AMEX60DD025708 | LOC105897400[nr] |
| AMEX60DDU001006818 | AMEX60DDU001006818 |
| AMEX60DD054318 | CCT6A |
| AMEX60DD030426 | AMEX60DD030426 |
| AMEX60DDU001026586 | XELAEV_18041766MG[nr] |
| AMEX60DDU001020447 | AMEX60DDU001020447 |
| AMEX60DD039136 | NETO1 |
| AMEX60DD038112 | PSMA2[nr] |
| AMEX60DDU001002647 | AMEX60DDU001002647 |
| AMEX60DD013405 | AMEX60DD013405 |
| AMEX60DD017041 | DBNDD1 |
| AMEX60DD022135 | CLDN12 |
| AMEX60DD019951 | PRDX1[hs] |
| AMEX60DD035530 | CITED2[nr] |
| AMEX60DD045384 | N/A |
| AMEX60DDU001002548 | AMEX60DDU001002548 |
| AMEX60DDU001029412 | LOC113407086[nr]\|CPNE8[hs] |
| AMEX60DD033553 | ADGRB3 |
| AMEX60DD050645 | AMEX60DD050645 |
| AMEX60DD002170 | DOCK10 |
| AMEX60DD037472 | DV515_00007157[nr]\|MOSPD1[hs] |
| AMEX60DDU001012651 | AMEX60DDU001012651 |
| AMEX60DDU001002979 | AMEX60DDU001002979 |
| AMEX60DD013412 | NAT16 |
| AMEX60DD026861 | IFFO1 |

| | |
|---|---|
| AMEX60DD030060 | GEMIN5 |
| AMEX60DDU001027464 | AMEX60DDU001027464 |
| AMEX60DD020354 | PARPI_0017508[nr]\|RAB40C[hs] |
| AMEX60DDU001005907 | AMEX60DDU001005907 |
| AMEX60DD016502 | AMEX60DD016502 |
| AMEX60DDU001032641 | AMEX60DDU001032641 |
| AMEX60DDU001034366 | AMEX60DDU001034366 |
| AMEX60DD032400 | AMEX60DD032400 |
| AMEX60DD056622 | AMEX60DD056622 |
| AMEX60DD012605 | SPEN[nr] |
| AMEX60DD037979 | AMEX60DD037979 |
| AMEX60DD019384 | FOXD3 |
| AMEX60DD026835 | AMEX60DD026835 |
| AMEX60DD006607 | AB205_0050790[nr]\|KCNA1[hs] |
| AMEX60DDU001000205 | AMEX60DDU001000205 |
| AMEX60DD011506 | RPUSD2[nr]\|FLJ31409[hs] |
| AMEX60DD003006 | FYTTD1 |
| AMEX60DD008033 | ZC3HC1 |
| AMEX60DDU001007485 | KARS1 |
| AMEX60DD056256 | ARPC2 |
| AMEX60DD040029 | LOC115478650[nr] |
| AMEX60DD053864 | AMEX60DD053864 |
| AMEX60DD024559 | SNRPA[nr] |
| AMEX60DD056508 | LOC114789697[nr] |
| AMEX60DDU001035986 | AMEX60DDU001035986 |
| AMEX60DD012197 | HEATR5A |
| AMEX60DD021403 | LOC108698306[nr]\|HIGD1A[hs] |
| AMEX60DD045778 | ADGRA3 |
| AMEX60DDU001014647 | ROHU_007131[nr] |
| AMEX60DD030298 | GABRA1 |
| AMEX60DD054479 | H355_011253[nr]\|ALKBH4[hs] |
| AMEX60DD027572 | PREX1 |
| AMEX60DD015398 | LOC112547415[nr] |
| AMEX60DD046014 | MXD4 |
| AMEX60DD046305 | LOC103105273[nr]\|ZNF420[hs] |
| AMEX60DD034795 | LTV1 |
| AMEX60DD049445 | ELMOD1 |
| AMEX60DD006272 | MAPK11 |
| AMEX60DD021216 | ELFN1 |
| AMEX60DD049117 | WDFY2 |
| AMEX60DD025574 | LOC108800438[nr]\|SRPK3[hs] |
| AMEX60DD003739 | SEMA6D |
| AMEX60DD009054 | LOC106821896[nr]\|TMCC2[hs] |
| AMEX60DD053036 | LOC115482274[nr]\|ITPRIP[hs] |
| AMEX60DD024623 | LOC115073451[nr]\|HHIPL1[hs] |

| | |
|---|---|
| AMEX60DD022284 | TWISTNB[nr]\|POLR1F[hs] |
| AMEX60DD014299 | MAP2K2 |
| AMEX60DDU001035771 | AMEX60DDU001035771 |
| AMEX60DDU001026895 | AMEX60DDU001026895 |
| AMEX60DD047432 | AMEX60DD047432 |
| AMEX60DDU001021189 | DHX36.S[nr] |
| AMEX60DD017175 | LOC113409651[nr]\|KLHDC4[hs] |
| AMEX60DD055013 | LOC105357518[nr] |
| AMEX60DD020611 | AMEX60DD020611 |
| AMEX60DDU001039000 | LOC102461666[nr] |
| AMEX60DD054405 | LOC102577376[nr]\|TAF15[hs] |
| AMEX60DDU001041786 | LOC108698892[nr]\|ERV3-2[hs] |
| AMEX60DDU001018009 | AMEX60DDU001018009 |
| AMEX60DD002528 | SMC1B[nr] |
| AMEX60DDU001011152 | AMEX60DDU001011152 |
| AMEX60DDU001025748 | PIMREG[nr] |
| AMEX60DDU001032165 | AMEX60DDU001032165 |
| AMEX60DD026722 | LOC109975224[nr] |
| AMEX60DDU001040020 | LOC107982642[nr] |
| AMEX60DD056031 | C1QL2 |
| AMEX60DD044789 | BN2614_LOCUS6[nr]\|NDST3[hs] |
| AMEX60DD018603 | DHX9 |
| AMEX60DD006491 | ATXN10 |
| AMEX60DD049268 | SLC7A1 |
| AMEX60DDU001029972 | AMEX60DDU001029972 |
| AMEX60DDU001037156 | AMEX60DDU001037156 |
| AMEX60DD028902 | RAPGEF6[nr] |
| AMEX60DD055885 | ACVR2A |
| AMEX60DD005869 | AAES_15983[nr]\|RSPO1[hs] |
| AMEX60DD040255 | DCAF13 |
| AMEX60DD042499 | LOC104371679[nr]\|VCAN[hs] |
| AMEX60DD002198 | LOC101426031[nr]\|KIF1A[hs] |
| AMEX60DDU001024355 | AMEX60DDU001024355 |
| AMEX60DD047995 | LOC114552212[nr] |
| AMEX60DD019129 | PARPI_0013120[nr] |
| AMEX60DDU001010629 | AMEX60DDU001010629 |
| AMEX60DD022819 | FKBP14 |
| AMEX60DDU001003835 | AMEX60DDU001003835 |
| AMEX60DD013391 | LOC106702273[nr]\|ENV[hs] |
| AMEX60DD010135 | SMARCE1 |
| AMEX60DD046111 | REEP1 |
| AMEX60DD043777 | ANP32B[nr] |
| AMEX60DDU001039791 | ROHU_019343[nr]\|ENV[hs] |
| AMEX60DD045806 | FAM184B |
| AMEX60DDU001005578 | AMEX60DDU001005578 |

| | |
|---|---|
| AMEX60DD000479 | PIK3IP1 |
| AMEX60DD008269 | AMEX60DD008269 |
| AMEX60DD050847 | LOC114070049[nr]\|CACNA1B[hs] |
| AMEX60DDU001001928 | LOC108698892[nr] |
| AMEX60DD045344 | TENM3 |
| AMEX60DD031341 | CHMP6 |
| AMEX60DD017389 | TSTD1 |
| AMEX60DD024095 | RRP9 |
| AMEX60DD024720 | SLC1A5[nr] |
| AMEX60DD033382 | TDRP |
| AMEX60DDU001042230 | AMEX60DDU001042230 |
| AMEX60DDU001014457 | AMEX60DDU001014457 |
| AMEX60DDU001027264 | AMEX60DDU001027264 |
| AMEX60DD012643 | LOC115078114[nr]\|EIF4E2[hs] |
| AMEX60DD006744 | C2CD5 |
| AMEX60DDU001028664 | ROHU_037325[nr] |
| AMEX60DD025028 | VMD2[nr] |
| AMEX60DD000743 | LOC104149398[nr]\|SSH1[hs] |
| AMEX60DD032578 | AMEX60DD032578 |
| AMEX60DD025832 | ARL6IP1 |
| AMEX60DD039789 | AMEX60DD039789 |
| AMEX60DD039354 | CDH19[nr]\|CDH7[hs] |
| AMEX60DDU001015122 | AMEX60DDU001015122 |
| AMEX60DDU001012741 | AMEX60DDU001012741 |
| AMEX60DD017181 | FBXO31 |
| AMEX60DD045497 | TRMT9B |
| AMEX60DD011697 | AMEX60DD011697 |
| AMEX60DD045378 | STOX2 |
| AMEX60DD029770 | DCTN2.S[nr]\|DCTN2[hs] |
| AMEX60DDU001001562 | AMEX60DDU001001562 |
| AMEX60DD003082 | PHR.L[nr] |
| AMEX60DD026561 | AMEX60DD026561 |
| AMEX60DDU001042007 | LOC113069710[nr] |
| AMEX60DD011338 | BEGAIN |
| AMEX60DD047857 | CREG2 |
| AMEX60DD008251 | RXYLT1 |
| AMEX60DD016100 | PSMC4 |
| AMEX60DDU001002216 | GALNT14 |
| AMEX60DD029242 | SYNGR1 |
| AMEX60DD017735 | FTO |
| AMEX60DD054431 | ACY3[nr] |
| AMEX60DD029966 | LOC104149555[nr]\|TUBA1B[hs] |
| AMEX60DD038153 | IGFBP1 |
| AMEX60DDU001005096 | AMEX60DDU001005096 |
| AMEX60DD020537 | PTH1R |

| | |
|---|---|
| AMEX60DD017441 | AMEX60DD017441 |
| AMEX60DDU001008114 | AMEX60DDU001008114 |
| AMEX60DD036570 | PPP2R5D |
| AMEX60DD054437 | SRRM3[nr] |
| AMEX60DD025023 | LOC112114164[nr]\|HSA6077[hs] |
| AMEX60DDU001025999 | AMEX60DDU001025999 |
| AMEX60DDU001028570 | AMEX60DDU001028570 |
| AMEX60DDU001039161 | AMEX60DDU001039161 |
| AMEX60DDU001017951 | AMEX60DDU001017951 |
| AMEX60DDU001036382 | AMEX60DDU001036382 |
| AMEX60DDU001038196 | XELAEV_18041766MG[nr] |
| AMEX60DD055615 | LNPK |
| AMEX60DD028531 | LOC115096893[nr]\|CPNE1[hs] |
| AMEX60DD042095 | ESM1 |
| AMEX60DDU001038291 | VMD2[nr] |
| AMEX60DD003066 | ECEL1 |
| AMEX60DD003077 | LOC111606787[nr] |
| AMEX60DD012334 | LOC114789697[nr]\|ZFP2[hs] |
| AMEX60DDU001027598 | AMEX60DDU001027598 |
| AMEX60DD009159 | BYSL |
| AMEX60DD054939 | SLC43A2 |
| AMEX60DDU001026403 | LOC115088534[nr] |
| AMEX60DDU001021982 | AMEX60DDU001021982 |
| AMEX60DDU001027871 | LOC112547415[nr] |
| AMEX60DD041229 | AMEX60DD041229 |
| AMEX60DD027803 | ARL10[nr] |
| AMEX60DD022648 | OXSM |
| AMEX60DD031091 | PECAM1 |
| AMEX60DDU001010671 | E1301_TTI023775[nr]\|LOC100130764[hs] |
| AMEX60DD021189 | AMEX60DD021189 |
| AMEX60DD018968 | USP33 |
| AMEX60DDU001030301 | XELAEV_18005966MG[nr] |
| AMEX60DD003686 | AMEX60DD003686 |
| AMEX60DD055056 | ADAM23 |
| AMEX60DDU001003814 | AMEX60DDU001003814 |
| AMEX60DD043822 | TSTD2 |
| AMEX60DD004245 | TLE3 |
| AMEX60DD034548 | EGLN1[nr] |
| AMEX60DD039777 | TOX |
| AMEX60DD010755 | LOC115080798[nr]\|HSPA1L[hs] |
| AMEX60DD021847 | LOC106705729[nr] |
| AMEX60DD044130 | DNAJA1 |
| AMEX60DD050274 | LOC114139425[nr] |
| AMEX60DDU001001272 | ZBED9[hs] |
| AMEX60DDU001024543 | AMEX60DDU001024543 |

| | |
|---|---|
| AMEX60DD024106 | TMEM115 |
| AMEX60DD050966 | AMEX60DD050966 |
| AMEX60DDU001001001 | L1TD1-LIKE[nr] |
| AMEX60DDU001037584 | AMEX60DDU001037584 |
| AMEX60DD020359 | MCRIP2 |
| AMEX60DD036463 | DLK2 |
| AMEX60DDU001014551 | AMEX60DDU001014551 |
| AMEX60DDU001038287 | MR1[hs] |
| AMEX60DD054045 | AMEX60DD054045 |
| AMEX60DDU001040354 | AMEX60DDU001040354 |
| AMEX60DD028270 | STX1B |
| AMEX60DD001121 | PEBP1 |
| AMEX60DD002851 | RHOBTB2 |
| AMEX60DDU001016880 | AMEX60DDU001016880 |
| AMEX60DD030663 | ARHGAP44[nr] |
| AMEX60DD029968 | LMBR1L |
| AMEX60DDU001016336 | AMEX60DDU001016336 |
| AMEX60DD026991 | LOC106895496[nr]\|CHRNA4[hs] |
| AMEX60DD032750 | AMEX60DD032750 |
| AMEX60DD014522 | LOC115480952[nr] |
| AMEX60DD011172 | LOC111148629[nr]\|VASH1[hs] |
| AMEX60DDU001002720 | AMEX60DDU001002720 |
| AMEX60DD040939 | AMEX60DD040939 |
| AMEX60DD041959 | PTGER4 |
| AMEX60DD048216 | AMEX60DD048216 |
| AMEX60DD010808 | RGL2 |
| AMEX60DDU001002644 | AMEX60DDU001002644 |
| AMEX60DD038109 | C2H7ORF25[nr]\|C7ORF25[hs] |
| AMEX60DD027475 | AMEX60DD027475 |
| AMEX60DD040604 | SLC45A4[nr] |
| AMEX60DD017327 | LMTK3 |
| AMEX60DDU001001708 | AMEX60DDU001001708 |
| AMEX60DDU001020914 | AMEX60DDU001020914 |
| AMEX60DD038765 | AMEX60DD038765 |
| AMEX60DD050551 | ADGRD2[nr] |
| AMEX60DD044266 | PPP3CA |
| AMEX60DD017179 | MAP1LC3B |
| AMEX60DD010885 | AMEX60DD010885 |
| AMEX60DD046938 | GTF2E1 |
| AMEX60DD024660 | INAFM1[nr]\|INAFM2[hs] |
| AMEX60DD015311 | CDH8 |
| AMEX60DD051528 | AMEX60DD051528 |
| AMEX60DD000072 | RAN[nr] |
| AMEX60DDU001035761 | LOC106523282[nr] |
| AMEX60DD025998 | LOC106705746[nr] |

| | |
|---|---|
| AMEX60DD001236 | CNNM3 |
| AMEX60DDU001015070 | AMEX60DDU001015070 |
| AMEX60DD021789 | NRP1 |
| AMEX60DDU001001534 | AMEX60DDU001001534 |
| AMEX60DD039965 | LOC115356824[nr] |
| AMEX60DD002989 | DOCK5 |
| AMEX60DDU001025280 | AMEX60DDU001025280 |
| AMEX60DD004252 | MORF4L1 |
| AMEX60DD001149 | KREMEN1 |
| AMEX60DD019635 | RAB3B[nr]\|RAB3A[hs] |
| AMEX60DD048008 | AMEX60DD048008 |
| AMEX60DD022322 | GLCCI1 |
| AMEX60DD008237 | XPOT |
| AMEX60DD000744 | SSH1 |
| AMEX60DD029340 | RND1 |
| AMEX60DD033691 | BCKDHB |
| AMEX60DD019636 | RAB3B[nr]\|RAB3C[hs] |
| AMEX60DD051147 | TARDBP |
| AMEX60DD007392 | LOC115481786[nr] |
| AMEX60DD019156 | TMED5 |
| AMEX60DD032490 | AMEX60DD032490 |
| AMEX60DDU001003637 | AMEX60DDU001003637 |
| AMEX60DD029929 | ERBB3 |
| AMEX60DD027390 | AMEX60DD027390 |
| AMEX60DD003483 | NR2F2 |
| AMEX60DD006364 | PUS7L |
| AMEX60DD026724 | AMEX60DD026724 |
| AMEX60DD006649 | RERG |
| AMEX60DD035757 | NUP35 |
| AMEX60DD056489 | TXPB_URIBO1[nr]\|PGBD4[hs] |
| AMEX60DD051127 | STAMBPL1 |
| AMEX60DD027701 | UBTD2 |
| AMEX60DD012692 | AMEX60DD012692 |
| AMEX60DD013379 | AMEX60DD013379 |
| AMEX60DD019068 | AMEX60DD019068 |
| AMEX60DD028254 | VKORC1[nr]\|VKORC1L1[hs] |
| AMEX60DD034635 | LOC101345737[nr]\|RAB4A[hs] |
| AMEX60DD028362 | TLCD3B |
| AMEX60DD012232 | RALGAPA1 |
| AMEX60DD021173 | LOC115076097[nr] |
| AMEX60DD026862 | NOP2 |
| AMEX60DDU001036158 | AMEX60DDU001036158 |
| AMEX60DD034047 | FOXO3 |
| AMEX60DDU001003715 | AMEX60DDU001003715 |
| AMEX60DD013968 | SUGP2 |

| | |
|---|---|
| AMEX60DDU001035070 | AMEX60DDU001035070 |
| AMEX60DD051172 | CTNNBIP1 |
| AMEX60DD051100 | AMEX60DD051100 |
| AMEX60DD051308 | NADK |
| AMEX60DD038614 | RNF152 |
| AMEX60DD044922 | MGAT4D.L[nr]\|MGAT4B[hs] |
| AMEX60DD055513 | AMEX60DD055513 |
| AMEX60DD037097 | LOC115474854[nr]\|LHFPL1[hs] |
| AMEX60DD002235 | FARP2 |
| AMEX60DDU001003147 | AMEX60DDU001003147 |
| AMEX60DDU001037466 | AMEX60DDU001037466 |
| AMEX60DD029916 | AMEX60DD029916 |
| AMEX60DD001652 | MCF2L2[nr]\|MCF2L[hs] |
| AMEX60DD009747 | AB205_0134110[nr] |
| AMEX60DD056308 | CFAP65 |
| AMEX60DD010888 | LOC115080527[nr] |
| AMEX60DD010554 | AMEX60DD010554 |
| AMEX60DDU001014506 | LOC107392026[nr]\|ZNF862[hs] |
| AMEX60DD040754 | SCRIB |
| AMEX60DDU001021174 | LOC110091589[nr]\|VWA5B2[hs] |
| AMEX60DD029625 | DR999_PMT14017[nr]\|DAZAP2[hs] |
| AMEX60DD005080 | LMO2 |
| AMEX60DD040407 | SNTB1 |
| AMEX60DDU001014731 | AMEX60DDU001014731 |
| AMEX60DD013870 | CCDC124 |
| AMEX60DD031791 | FBXL12 |
| AMEX60DDU001037876 | AMEX60DDU001037876 |
| AMEX60DDU001041523 | AMEX60DDU001041523 |
| AMEX60DD033205 | LPIN1 |
| AMEX60DD055362 | FAM207A |
| AMEX60DD007462 | PRKAR2B |
| AMEX60DDU001009461 | LOC102361187[nr] |
| AMEX60DD043265 | AMEX60DD043265 |
| AMEX60DDU001010721 | AMEX60DDU001010721 |
| AMEX60DD019402 | PATJ |
| AMEX60DD000543 | AMEX60DD000543 |
| AMEX60DD007326 | PITPNM1 |
| AMEX60DD037977 | LRRFIP2 |
| AMEX60DDU001021955 | AMEX60DDU001021955 |
| AMEX60DD003375 | MAP1A |
| AMEX60DD027056 | PRPF6 |
| AMEX60DD023220 | LHFPL4 |
| AMEX60DD028207 | LOC111154306[nr]\|PRSS27[hs] |
| AMEX60DD054793 | AMEX60DD054793 |
| AMEX60DD025425 | LOC103305729[nr]\|ZNF3[hs] |

| | |
|---|---|
| AMEX60DDU001020760 | AMEX60DDU001020760 |
| AMEX60DD043718 | SOWAHB |
| AMEX60DD035653 | B3GNT2[nr] |
| AMEX60DD010875 | LOC115459444[nr]\|TAP1[hs] |
| AMEX60DD024394 | ALKBH6 |
| AMEX60DDU001013343 | LOC114593837[nr] |
| AMEX60DD007882 | CPT1A[nr]\|CHKB-CPT1B[hs] |
| AMEX60DD024421 | AMEX60DD024421 |
| AMEX60DDU001000351 | LOC115458276[nr]\|LTBR[hs] |
| AMEX60DDU001015170 | LOC106538964[nr] |
| AMEX60DD055176 | WDR75 |
| AMEX60DD002696 | DR999_PMT10997[nr]\|AMER3[hs] |
| AMEX60DDU001007886 | AMEX60DDU001007886 |
| AMEX60DDU001038177 | AMEX60DDU001038177 |
| AMEX60DD033397 | LOC102358370[nr]\|KBTBD11[hs] |
| AMEX60DDU001035299 | AMEX60DDU001035299 |
| AMEX60DD050351 | CZH9ORF78[nr]\|C9ORF78[hs] |
| AMEX60DD028065 | PRDM9[nr] |
| AMEX60DD003005 | PPP2R2A |
| AMEX60DD045969 | ADRA2C[nr] |
| AMEX60DD019620 | ZFYVE9 |
| AMEX60DD043146 | TJP2 |
| AMEX60DD002243 | HDLBP |
| AMEX60DD052405 | PAOX |
| AMEX60DD036641 | AMEX60DD036641 |
| AMEX60DDU001018793 | AMEX60DDU001018793 |
| AMEX60DD003419 | HACD3 |
| AMEX60DD036444 | TMEM63B |
| AMEX60DDU001015435 | AMEX60DDU001015435 |
| AMEX60DDU001015730 | AMEX60DDU001015730 |
| AMEX60DD034765 | SEC23B |
| AMEX60DD009887 | GRN |
| AMEX60DD039645 | NOL4 |
| AMEX60DD042680 | NUDT12 |
| AMEX60DDU001023305 | AMEX60DDU001023305 |
| AMEX60DD034145 | MAN1A1 |
| AMEX60DDU001006139 | AMEX60DDU001006139 |
| AMEX60DD019971 | LOC108791230[nr] |
| AMEX60DDU001028304 | AMEX60DDU001028304 |
| AMEX60DD003719 | LYSMD2 |
| AMEX60DD056072 | AMEX60DD056072 |
| AMEX60DD003266 | AMEX60DD003266 |
| AMEX60DD034539 | RHOU |
| AMEX60DD047779 | LOC108801218[nr] |
| AMEX60DDU001032677 | AMEX60DDU001032677 |

| | |
|---|---|
| AMEX60DD008357 | CHPT1 |
| AMEX60DDU001033923 | AMEX60DDU001033923 |
| AMEX60DD019497 | AMEX60DD019497 |
| AMEX60DDU001023911 | AMEX60DDU001023911 |
| AMEX60DDU001010883 | AMEX60DDU001010883 |
| AMEX60DD047230 | CBR1.1.L[nr]\|CBR1[hs] |
| AMEX60DDU001030852 | RTL1 |
| AMEX60DD045976 | LRPAP1 |
| AMEX60DDU001021474 | LOC102461666[nr] |
| AMEX60DDU001040465 | AMEX60DDU001040465 |
| AMEX60DD041282 | INTS10 |
| AMEX60DD010480 | AMEX60DD010480 |
| AMEX60DD040760 | AMEX60DD040760 |
| AMEX60DD009048 | KLHDC8A |
| AMEX60DD037943 | CLASP2 |
| AMEX60DD054390 | AP2B1 |
| AMEX60DD024802 | CLPTM1 |
| AMEX60DD046248 | CUNH20ORF27[nr]\|C20ORF27[hs] |
| AMEX60DDU001030106 | AMEX60DDU001030106 |
| AMEX60DDU001023840 | UY3_00081[nr] |
| AMEX60DD010438 | LOC115085688[nr] |
| AMEX60DD031300 | OXLD1[nr] |
| AMEX60DDU001011413 | AMEX60DDU001011413 |
| AMEX60DD010058 | DHX58 |
| AMEX60DD031104 | CEP95 |
| AMEX60DD047860 | MAP4K4 |
| AMEX60DDU001037782 | AMEX60DDU001037782 |
| AMEX60DDU001006402 | AMEX60DDU001006402 |
| AMEX60DDU001032786 | AMEX60DDU001032786 |
| AMEX60DDU001003144 | LOC108795139[nr]\|GPR12[hs] |
| AMEX60DD055190 | C2ORF88[hs] |
| AMEX60DD055311 | TYW5[nr] |
| AMEX60DD055475 | LOC115093936[nr]\|AGAP1[hs] |
| AMEX60DD027540 | AMEX60DD027540 |
| AMEX60DD005893 | GRIK3 |
| AMEX60DD010087 | HAP1[nr]\|TRAK1[hs] |
| AMEX60DD044632 | PLAA |
| AMEX60DD043663 | DCK.1[nr] |
| AMEX60DD032087 | AMEX60DD032087 |
| AMEX60DD019880 | UROD |
| AMEX60DDU001016986 | LOC106702022[nr]\|ENV[hs] |
| AMEX60DDU001007471 | AMEX60DDU001007471 |
| AMEX60DD013580 | TMEM259 |
| AMEX60DD054307 | LOC112543511[nr] |
| AMEX60DD022222 | ANKIB1 |

| | |
| --- | --- |
| AMEX60DDU001011551 | E1301_TTI023775[nr] |
| AMEX60DD014558 | VMAC |
| AMEX60DD032420 | AMEX60DD032420 |
| AMEX60DD042938 | CHSY3 |
| AMEX60DDU001025592 | AMEX60DDU001025592 |
| AMEX60DD005627 | NUDC[hs] |
| AMEX60DD037786 | PARPI_0002094[nr]\|PRPS1[hs] |
| AMEX60DD026997 | EEF1A2 |
| AMEX60DD001703 | PPP1R2 |
| AMEX60DD032990 | EVA1A |
| AMEX60DD050614 | CNTRL[nr] |
| AMEX60DD039103 | AMEX60DD039103 |
| AMEX60DD031720 | LOC115080132[nr]\|PKN2[hs] |
| AMEX60DD008330 | ATP23 |
| AMEX60DD004590 | AMEX60DD004590 |
| AMEX60DD050929 | TRAF2 |
| AMEX60DD048049 | AMEX60DD048049 |
| AMEX60DD030919 | KCTD2 |
| AMEX60DDU001019873 | LOC115825445[nr] |
| AMEX60DD051120 | AMEX60DD051120 |
| AMEX60DD046374 | DQX1 |
| AMEX60DD033521 | PTP4A1 |
| AMEX60DD013581 | AMEX60DD013581 |
| AMEX60DD002960 | LOXL2 |
| AMEX60DD044308 | GAR1 |
| AMEX60DD028159 | LOC103066184[nr]\|LOC90346[hs] |
| AMEX60DD054890 | SRR[nr] |
| AMEX60DD044147 | AMEX60DD044147 |
| AMEX60DDU001007911 | AMEX60DDU001007911 |
| AMEX60DD024153 | MANF |
| AMEX60DD041936 | EGFLAM |
| AMEX60DDU001023405 | AMEX60DDU001023405 |
| AMEX60DD055597 | HNRNPA3.L[nr]\|HNRNPA3[hs] |
| AMEX60DDU001021644 | D9C73_028124[nr] |
| AMEX60DD018273 | PRDX6.S[nr]\|PRDX6[hs] |
| AMEX60DD016811 | UBQLN4.L[nr]\|UBQLN4[hs] |
| AMEX60DD048205 | GYG2 |
| AMEX60DD002940 | TCIM |
| AMEX60DD006583 | TIGAR |
| AMEX60DD000620 | LRRC43 |
| AMEX60DD040817 | BOP1 |
| AMEX60DD036475 | POLR1C |
| AMEX60DD040573 | KHDRBS3 |
| AMEX60DD046750 | AMEX60DD046750 |
| AMEX60DD006320 | MET |

| | |
|---|---|
| AMEX60DD025452 | LOC114595149[nr] |
| AMEX60DDU001001705 | AMEX60DDU001001705 |
| AMEX60DD049394 | LOC103164789[nr] |
| AMEX60DDU001012032 | ROHU_000406[nr] |
| AMEX60DD033632 | FILIP1 |
| AMEX60DD011271 | AMEX60DD011271 |
| AMEX60DD018022 | LOC112114213[nr]\|GBP4[hs] |
| AMEX60DD043908 | TSC22D2 |
| AMEX60DD050181 | AMEX60DD050181 |
| AMEX60DD040525 | EFR3A |
| AMEX60DD030848 | AMEX60DD030848 |
| AMEX60DD028824 | SPRY4 |
| AMEX60DD027331 | RAE1 |
| AMEX60DD014756 | ERO1A |
| AMEX60DD046059 | AMEX60DD046059 |
| AMEX60DD011082 | KIF26A |
| AMEX60DD035372 | AMEX60DD035372 |
| AMEX60DD027083 | AMEX60DD027083 |
| AMEX60DD026269 | CARHSP1 |
| AMEX60DD031103 | DDX5 |
| AMEX60DD046641 | PDCL |
| AMEX60DD010512 | STK19 |
| AMEX60DD010762 | LOC102346302[nr]\|NPDC1[hs] |
| AMEX60DD043304 | LOC109700025[nr]\|GNAQ[hs] |
| AMEX60DD029193 | SREBF2 |
| AMEX60DD008093 | LOC115658026[nr]\|TUBA1A[hs] |
| AMEX60DDU001009107 | AMEX60DDU001009107 |
| AMEX60DDU001004267 | LOC102444972[nr] |
| AMEX60DD040262 | RIMS2 |
| AMEX60DD038963 | LOC113837993[nr] |
| AMEX60DD047239 | AMEX60DD047239 |
| AMEX60DD015390 | PDP2 |
| AMEX60DD051719 | LOC109918545[nr]\|ALOX5[hs] |
| AMEX60DD005836 | SF3A3 |
| AMEX60DD006166 | AB205_0023440[nr]\|MYCL[hs] |
| AMEX60DD035873 | LOC101937472[nr]\|NRXN1[hs] |
| AMEX60DD021431 | LITAF |
| AMEX60DD020447 | METTL22 |
| AMEX60DD025050 | RNASEH2C |
| AMEX60DD014640 | LOC115096378[nr]\|PRAM1[hs] |
| AMEX60DDU001001201 | AMEX60DDU001001201 |
| AMEX60DD011427 | DR999_PMT00447[nr]\|SYNE3[hs] |
| AMEX60DDU001017058 | AMEX60DDU001017058 |
| AMEX60DDU001000102 | ASZ78_005058[nr]\|FAM98A[hs] |
| AMEX60DD008409 | MBLAC1[nr] |

| | |
|---|---|
| AMEX60DD027804 | NOP16 |
| AMEX60DD019354 | DNAJC6 |
| AMEX60DDU001007096 | AMEX60DDU001007096 |
| AMEX60DDU001025493 | PSMB9 |
| AMEX60DDU001037948 | LOC114595149[nr] |
| AMEX60DD031961 | LOC115181669[nr]\|MUC4[hs] |
| AMEX60DD023437 | TXNRD3 |
| AMEX60DDU001005948 | AMEX60DDU001005948 |
| AMEX60DD013901 | ABHD8 |
| AMEX60DD054251 | LOC102939238[nr]\|SEPTIN4[hs] |
| AMEX60DD028018 | PKMYT1 |
| AMEX60DD050317 | DOLK |
| AMEX60DD026220 | SMARCD3 |
| AMEX60DD021200 | EIF3B |
| AMEX60DD033107 | WDR35 |
| AMEX60DD020334 | AMEX60DD020334 |
| AMEX60DD042056 | GSONMT00004679001[nr]\|PARP8[hs] |
| AMEX60DD027511 | LOC115097024[nr]\|CTSA[hs] |
| AMEX60DDU001033753 | AMEX60DDU001033753 |
| AMEX60DDU001004895 | AMEX60DDU001004895 |
| AMEX60DD020809 | TBL3 |
| AMEX60DDU001031851 | XELAEV_18000510MG[nr] |
| AMEX60DD003871 | CELF6[nr]\|CELF4[hs] |
| AMEX60DD031422 | CYTH1[hs] |
| AMEX60DD051624 | CUEDC2 |
| AMEX60DD009721 | LIMD2 |
| AMEX60DD045763 | CCDC149 |
| AMEX60DD047829 | AFF3 |
| AMEX60DD025642 | PLXNA3 |
| AMEX60DD052987 | BORCS7.S[nr]\|BORCS7[hs] |
| AMEX60DD038354 | LOC115085032[nr] |
| AMEX60DDU001023673 | AMEX60DDU001023673 |
| AMEX60DD006599 | RAD51AP1 |
| AMEX60DDU001005137 | AMEX60DDU001005137 |
| AMEX60DD015202 | RNF115 |
| AMEX60DD000542 | AMEX60DD000542 |
| AMEX60DD048958 | AMEX60DD048958 |
| AMEX60DD056172 | GSONMT00027580001[nr] |
| AMEX60DD045392 | SLC25A4[nr]\|SLC25A5[hs] |
| AMEX60DD027171 | HM13.S[nr]\|HM13[hs] |
| AMEX60DD013404 | LOC108698892[nr]\|LOC105373926[hs] |
| AMEX60DDU001008530 | AMEX60DDU001008530 |
| AMEX60DD046488 | LOC108803328[nr]\|ZNF84[hs] |
| AMEX60DD049589 | LOC108788772[nr]\|MTNR1A[hs] |
| AMEX60DD030073 | FAM114A2 |

| | |
|---|---|
| AMEX60DD001648 | ATP11B |
| AMEX60DDU001007745 | LOC115100352[nr]\|FMO5[hs] |
| AMEX60DD021444 | AMEX60DD021444 |
| AMEX60DD054926 | WDR81.L[nr]\|WDR81[hs] |
| AMEX60DD056592 | AMEX60DD056592 |
| AMEX60DDU001013612 | AMEX60DDU001013612 |
| AMEX60DDU001009357 | AMEX60DDU001009357 |
| AMEX60DD023310 | PIM1.S[nr] |
| AMEX60DDU001003799 | DUS4L |
| AMEX60DD023786 | PSMD6 |
| AMEX60DD041524 | DNAJB5 |
| AMEX60DD044672 | AMEX60DD044672 |
| AMEX60DD040305 | TMEM74 |
| AMEX60DD007465 | N/A |
| AMEX60DD004527 | IGF2[nr]\|INS-IGF2[hs] |
| AMEX60DD010541 | AMEX60DD010541 |
| AMEX60DDU001000930 | AMEX60DDU001000930 |
| AMEX60DD009518 | LOC102355909[nr]\|BCAR1[hs] |
| AMEX60DDU001018041 | AMEX60DDU001018041 |
| AMEX60DD027354 | FAM210B |
| AMEX60DD024659 | AMEX60DD024659 |
| AMEX60DD039220 | TSHZ1 |
| AMEX60DDU001036813 | AMEX60DDU001036813 |
| AMEX60DD033277 | YWHAQ |
| AMEX60DD029701 | PTGES3 |
| AMEX60DD000942 | SEC14L2 |
| AMEX60DDU001012621 | AMEX60DDU001012621 |
| AMEX60DDU001028785 | LOC108717559[nr] |
| AMEX60DD041434 | DUI87_11347[nr] |
| AMEX60DD042985 | S1PR3 |
| AMEX60DD031384 | RNF213[nr]\|KIAA1618[hs] |
| AMEX60DD026305 | ZYX |
| AMEX60DD016830 | AMEX60DD016830 |
| AMEX60DD009460 | N/A |
| AMEX60DD045217 | AMEX60DD045217 |
| AMEX60DDU001036770 | AMEX60DDU001036770 |
| AMEX60DD019321 | C10H1ORF141[nr] |
| AMEX60DD016557 | AMEX60DD016557 |
| AMEX60DD032549 | PPM1G |
| AMEX60DD049804 | PPME1 |
| AMEX60DDU001039990 | AMEX60DDU001039990 |
| AMEX60DD018552 | IVNS1ABP |
| AMEX60DD036270 | SDE2 |
| AMEX60DD027364 | PARPI_0008888[nr]\|CBLN4[hs] |
| AMEX60DD024427 | SPRED3[nr]\|SPRED2[hs] |

| | |
| --- | --- |
| AMEX60DDU001009934 | AMEX60DDU001009934 |
| AMEX60DD037066 | ABCB7 |
| AMEX60DD019252 | ERICH3[hs] |
| AMEX60DD031908 | LOC113421219[nr]\|WDR83OS[hs] |
| AMEX60DD018332 | AMEX60DD018332 |
| AMEX60DD040900 | LOC110145427[nr]\|ZNF268[hs] |
| AMEX60DDU001039518 | AMEX60DDU001039518 |
| AMEX60DDU001038007 | AMEX60DDU001038007 |
| AMEX60DD055797 | CD302 |
| AMEX60DDU001011230 | AMEX60DDU001011230 |
| AMEX60DDU001016400 | AMEX60DDU001016400 |
| AMEX60DD046300 | FBXO41 |
| AMEX60DD035527 | HECA |
| AMEX60DD041880 | RAD1 |
| AMEX60DDU001016688 | ROHU_037325[nr]\|NYNRIN[hs] |
| AMEX60DDU001040536 | AMEX60DDU001040536 |
| AMEX60DD031874 | ATG4D |
| AMEX60DD010913 | AMEX60DD010913 |
| AMEX60DD050947 | EXD3 |
| AMEX60DDU001017591 | AMEX60DDU001017591 |
| AMEX60DD038789 | AMEX60DD038789 |
| AMEX60DD020889 | AMEX60DD020889 |
| AMEX60DD053007 | PDCD11[nr] |
| AMEX60DD036131 | AMEX60DD036131 |
| AMEX60DD037446 | LOC115371027[nr] |
| AMEX60DDU001037310 | AMEX60DDU001037310 |
| AMEX60DDU001011540 | AMEX60DDU001011540 |
| AMEX60DD024233 | AMEX60DD024233 |
| AMEX60DDU001011552 | AMEX60DDU001011552 |
| AMEX60DD051238 | B3GALT6 |
| AMEX60DDU001025302 | AMEX60DDU001025302 |
| AMEX60DDU001008807 | AMEX60DDU001008807 |
| AMEX60DD028677 | ARHGAP40[nr] |
| AMEX60DDU001015217 | AMEX60DDU001015217 |
| AMEX60DD015409 | XAF1 |
| AMEX60DDU001034027 | AMEX60DDU001034027 |
| AMEX60DDU001009792 | AMEX60DDU001009792 |
| AMEX60DD051562 | VAMP2[nr] |
| AMEX60DDU001003489 | AMEX60DDU001003489 |
| AMEX60DD048632 | MBNL2[nr] |
| AMEX60DD025089 | NUDT22 |
| AMEX60DD016249 | PRR12 |
| AMEX60DDU001042194 | AMEX60DDU001042194 |
| AMEX60DD048778 | SPRY2 |
| AMEX60DD032036 | AMEX60DD032036 |

| | |
|---|---|
| AMEX60DDU001018475 | ROHU_019343[nr]\|ENV[hs] |
| AMEX60DD047309 | AMEX60DD047309 |
| AMEX60DD053138 | GPAM |
| AMEX60DDU001002537 | AMEX60DDU001002537 |
| AMEX60DD050128 | AMEX60DD050128 |
| AMEX60DD038278 | RPP40 |
| AMEX60DDU001021077 | AMEX60DDU001021077 |
| AMEX60DDU001021285 | AMEX60DDU001021285 |
| AMEX60DDU001015390 | LOC106705746[nr]\|LOC105373926[hs] |
| AMEX60DD023937 | AMEX60DD023937 |
| AMEX60DD046979 | GRAMD1C |
| AMEX60DDU001019025 | AMEX60DDU001019025 |
| AMEX60DD056282 | PLCD4[nr]\|PLCD3[hs] |
| AMEX60DDU001005243 | AMEX60DDU001005243 |
| AMEX60DDU001041519 | AMEX60DDU001041519 |
| AMEX60DD010039 | LOC108788932[nr]\|STAT5B[hs] |
| AMEX60DD022721 | CADR_000020217[nr]\|TCAIM[hs] |
| AMEX60DDU001002408 | AMEX60DDU001002408 |
| AMEX60DD049082 | TSC22D1 |
| AMEX60DD045133 | AMEX60DD045133 |
| AMEX60DDU001008363 | AMEX60DDU001008363 |
| AMEX60DDU001007921 | AMEX60DDU001007921 |
| AMEX60DDU001009359 | AMEX60DDU001009359 |
| AMEX60DD005976 | LOC113037907[nr]\|SMIM12[hs] |
| AMEX60DD041708 | SKOR2 |
| AMEX60DD014122 | PGPEP1 |
| AMEX60DD021642 | PTPRN2 |
| AMEX60DDU001028589 | ROHU_019343[nr]\|ENV[hs] |
| AMEX60DDU001027600 | AMEX60DDU001027600 |
| AMEX60DDU001023709 | AMEX60DDU001023709 |
| AMEX60DD006515 | MONAX_5E044250[nr]\|RAB3IP[hs] |
| AMEX60DDU001029343 | AMEX60DDU001029343 |
| AMEX60DD052360 | LOC115482434[nr]\|ANO7[hs] |
| AMEX60DDU001025379 | AMEX60DDU001025379 |
| AMEX60DD055584 | OSBPL6 |
| AMEX60DD028252 | TRIM69[hs] |
| AMEX60DD020448 | LOC101872848[nr]\|ABAT[hs] |
| AMEX60DDU001040653 | AMEX60DDU001040653 |
| AMEX60DD011524 | AMEX60DD011524 |
| AMEX60DD047145 | LOC101939760[nr] |
| AMEX60DD047812 | AMEX60DD047812 |
| AMEX60DDU001008319 | AMEX60DDU001008319 |
| AMEX60DDU001040786 | LOC108698892[nr]\|ERV3-2[hs] |
| AMEX60DD048703 | AMEX60DD048703 |
| AMEX60DD008883 | LOC106541085[nr]\|CYP2A13[hs] |

| | |
|---|---|
| AMEX60DD020304 | TRAP1[nr] |
| AMEX60DD042946 | LYRM7 |
| AMEX60DD004423 | CD151 |
| AMEX60DD014024 | TMEM38A |
| AMEX60DD039900 | KCNB2 |
| AMEX60DD041812 | ND1 |
| AMEX60DD004421 | PNPLA2 |
| AMEX60DD041678 | SIGLEC15 |
| AMEX60DD053432 | LYPA_23C011652[nr]\|ZNF84[hs] |
| AMEX60DD038055 | KIAA0895 |
| AMEX60DD048335 | DCBLD2 |
| AMEX60DD002282 | LOC106511726[nr] |
| AMEX60DD030344 | TENM2 |
| AMEX60DD003054 | COPS7B |
| AMEX60DDU001011824 | AMEX60DDU001011824 |
| AMEX60DD002787 | REEP4 |
| AMEX60DD042442 | PTCD2 |
| AMEX60DD004182 | AMEX60DD004182 |
| AMEX60DDU001011966 | LOC105357518[nr] |
| AMEX60DDU001019751 | AMEX60DDU001019751 |
| AMEX60DDU001021037 | AMEX60DDU001021037 |
| AMEX60DD053498 | AMEX60DD053498 |
| AMEX60DDU001017441 | AMEX60DDU001017441 |
| AMEX60DD038437 | GMPR[nr] |
| AMEX60DD029371 | TOM1 |
| AMEX60DD002031 | LOC107604018[nr] |
| AMEX60DD038539 | AMEX60DD038539 |
| AMEX60DD054416 | AMEX60DD054416 |
| AMEX60DD004436 | AP2A2 |
| AMEX60DD011206 | AMEX60DD011206 |
| AMEX60DD018333 | AMEX60DD018333 |
| AMEX60DD004344 | AMEX60DD004344 |
| AMEX60DDU001021044 | AMEX60DDU001021044 |
| AMEX60DD031971 | CALR |
| AMEX60DD033526 | AMEX60DD033526 |
| AMEX60DD046101 | LOC112107653[nr] |
| AMEX60DD052064 | AMEX60DD052064 |
| AMEX60DD023484 | AMEX60DD023484 |
| AMEX60DD004706 | NUCB2 |
| AMEX60DD021390 | OXSR1 |
| AMEX60DD005003 | HTATIP2.L[nr]\|HTATIP2[hs] |
| AMEX60DD045900 | LOC115302542[nr]\|JAKMIP1[hs] |
| AMEX60DD047600 | FUNDC1 |
| AMEX60DD016235 | LOC115466638[nr]\|ZBED1[hs] |
| AMEX60DD027468 | DDX27 |

| | |
|---|---|
| AMEX60DD047180 | ETS2 |
| AMEX60DD055606 | AB205_0035640[nr]\|HOXD1[hs] |
| AMEX60DD047755 | GABRB3 |
| AMEX60DD004879 | HIPK3 |
| AMEX60DDU001040057 | LOC108698892[nr] |
| AMEX60DD038890 | PHACTR1 |
| AMEX60DD041169 | LOC102944588[nr]\|GIMAP4[hs] |
| AMEX60DDU001022491 | ZNF300[nr]\|ZNF268[hs] |
| AMEX60DD045926 | LOC101880145[nr]\|TBC1D14[hs] |
| AMEX60DD019187 | PRPF38B |
| AMEX60DD028453 | IMPA2 |
| AMEX60DD041340 | TESK1 |
| AMEX60DD029883 | AMEX60DD029883 |
| AMEX60DDU001029310 | AMEX60DDU001029310 |
| AMEX60DD015375 | DYNC1LI2 |
| AMEX60DD004496 | LOC115469673[nr]\|MUC5AC[hs] |
| AMEX60DD053505 | AMEX60DD053505 |
| AMEX60DD047864 | AMEX60DD047864 |
| AMEX60DD048018 | ST6GAL2 |
| AMEX60DDU001029122 | LOC115648873[nr] |
| AMEX60DDU001010992 | AMEX60DDU001010992 |
| AMEX60DD026029 | LOC115084003[nr]\|NGFR[hs] |
| AMEX60DD056133 | RALB |
| AMEX60DD001159 | AAES_142837[nr]\|CCDC117[hs] |
| AMEX60DDU001002676 | LOC111922776[nr] |
| AMEX60DD056575 | LOC114789635[nr]\|ZNF420[hs] |
| AMEX60DD005843 | MANEAL |
| AMEX60DD035962 | DYNC2LI1 |
| AMEX60DD047328 | LOC112124730[nr]\|CFAP298[hs] |
| AMEX60DD013718 | LOC110492400[nr]\|LOC105373926[hs] |
| AMEX60DD039942 | ZFHX4 |
| AMEX60DD028729 | CREBRF |
| AMEX60DDU001037529 | PARPI_0009967[nr] |
| AMEX60DD008071 | CHCHD3.L[nr]\|CHCHD3[hs] |
| AMEX60DD014384 | MBD3 |
| AMEX60DD054934 | AIFM3[hs] |
| AMEX60DD005829 | POU3F1 |
| AMEX60DDU001015694 | AMEX60DDU001015694 |
| AMEX60DD017651 | LOC109647092[nr]\|TAF4[hs] |
| AMEX60DD039412 | PTPN2 |
| AMEX60DDU001007639 | GCNT4 |
| AMEX60DD004781 | IPO7 |
| AMEX60DD049953 | LOC112547842[nr] |
| AMEX60DD053624 | ST3GAL4[nr] |
| AMEX60DD000729 | FICD |

| | |
| --- | --- |
| AMEX60DD036108 | AMEX60DD036108 |
| AMEX60DD015004 | S100A1 |
| AMEX60DD011887 | ATL1 |
| AMEX60DD048700 | SLITRK5 |
| AMEX60DD005941 | PSMB2.S[nr] |
| AMEX60DD025629 | FLNA |
| AMEX60DD000155 | COMT |
| AMEX60DD014045 | USE1 |
| AMEX60DD004296 | TMEM86A |
| AMEX60DD027463 | CCNDBP1[nr] |
| AMEX60DD015967 | PSENEN |
| AMEX60DD036532 | TTBK1 |
| AMEX60DD021709 | PFKP |
| AMEX60DD002019 | AMEX60DD002019 |
| AMEX60DD027709 | ADRB2 |
| AMEX60DD008363 | CUNH12ORF45[nr]\|C12ORF45[hs] |
| AMEX60DD003757 | SHC4 |
| AMEX60DD005282 | LOC102346575[nr]\|SPSB3[hs] |
| AMEX60DD014862 | EFNA1 |
| AMEX60DD043250 | IDNK |
| AMEX60DD047296 | AMEX60DD047296 |
| AMEX60DD044128 | LOC115089332[nr]\|ACTL7A[hs] |
| AMEX60DDU001024135 | LOC109200410[nr] |
| AMEX60DDU001000982 | C11ORF96 |
| AMEX60DD016451 | LOC115080850[nr]\|CCDC106[hs] |
| AMEX60DD025368 | CADR_000006347[nr] |
| AMEX60DD012718 | LOC115457731[nr]\|SERP1[hs] |
| AMEX60DDU001016488 | AMEX60DDU001016488 |
| AMEX60DDU001032697 | VMD2[nr] |
| AMEX60DDU001020726 | AMEX60DDU001020726 |
| AMEX60DDU001042032 | AMEX60DDU001042032 |
| AMEX60DD032627 | AMEX60DD032627 |
| AMEX60DD025610 | TKTL1[nr]\|TKTL2[hs] |
| AMEX60DD013534 | LOC100092458[nr] |
| AMEX60DD020311 | COX1 |
| AMEX60DD005587 | AMEX60DD005587 |
| AMEX60DD055804 | TANC1 |
| AMEX60DDU001017473 | AMEX60DDU001017473 |
| AMEX60DD034058 | AMEX60DD034058 |
| AMEX60DD017535 | LOC104073242[nr]\|CDH13[hs] |
| AMEX60DD030710 | AMEX60DD030710 |
| AMEX60DDU001004217 | DPX16_1217[nr] |
| AMEX60DD049026 | NUDT15 |
| AMEX60DD012545 | FIS1 |
| AMEX60DD010824 | SLC39A7 |

| | |
|---|---|
| AMEX60DDU001026748 | AMEX60DDU001026748 |
| AMEX60DD000736 | D9C73_028124[nr]\|SELPLG[hs] |
| AMEX60DD008851 | SYT6 |
| AMEX60DD023230 | A6R68_18223[nr]\|ARPC4[hs] |
| AMEX60DD046481 | LOC108802514[nr]\|ZNF268[hs] |
| AMEX60DD025279 | LOC102454192[nr] |
| AMEX60DDU001006366 | AMEX60DDU001006366 |
| AMEX60DD042339 | DR999_PMT00741[nr]\|AGGF1[hs] |
| AMEX60DD039596 | AMEX60DD039596 |
| AMEX60DD022850 | EDNRB2[nr]\|EDNRB[hs] |
| AMEX60DDU001002279 | AMEX60DDU001002279 |
| AMEX60DDU001031334 | AMEX60DDU001031334 |
| AMEX60DDU001008843 | AMEX60DDU001008843 |
| AMEX60DD018831 | SLC30A7 |
| AMEX60DDU001021684 | AMEX60DDU001021684 |
| AMEX60DDU001013913 | AMEX60DDU001013913 |
| AMEX60DD009577 | SLC7A8 |
| AMEX60DDU001026935 | AMEX60DDU001026935 |
| AMEX60DDU001009990 | AMEX60DDU001009990 |
| AMEX60DD012035 | PLEK2 |
| AMEX60DD039570 | AQP4 |
| AMEX60DD005382 | STX12 |
| AMEX60DD013631 | PLPPR3 |
| AMEX60DD036580 | CNPY3 |
| AMEX60DD054788 | LOC102352863[nr] |
| AMEX60DDU001026806 | AMEX60DDU001026806 |
| AMEX60DDU001025887 | LOC106602272[nr]\|LOC105371409[hs] |
| AMEX60DD040602 | DENND3 |
| AMEX60DDU001027874 | AMEX60DDU001027874 |
| AMEX60DD028102 | DNAJA4 |
| AMEX60DDU001041455 | DPX16_12726[nr] |
| AMEX60DD010609 | AIF1 |
| AMEX60DD044562 | LPAR1 |
| AMEX60DD013616 | AMEX60DD013616 |
| AMEX60DD054029 | SLC37A2 |
| AMEX60DD055854 | CACNB4 |
| AMEX60DD042747 | LOC115088534[nr] |
| AMEX60DD025912 | EPN2 |
| AMEX60DD045451 | GTF2E1.2[nr]\|GTF2E1[hs] |
| AMEX60DD030043 | CYFIP2 |
| AMEX60DD029261 | NPTXR |
| AMEX60DD011295 | DIO2 |
| AMEX60DD051334 | RER1 |
| AMEX60DD029284 | AMEX60DD029284 |
| AMEX60DD047681 | DR999_PMT07626[nr] |

| | |
| --- | --- |
| AMEX60DD044115 | AAES_07144[nr]\|CPLX1[hs] |
| AMEX60DDU001010699 | AMEX60DDU001010699 |
| AMEX60DD018331 | NR5A2 |
| AMEX60DD022566 | KLF8 |
| AMEX60DD041601 | AMEX60DD041601 |
| AMEX60DD052065 | AMEX60DD052065 |
| AMEX60DDU001011157 | LOC108803380[nr]\|ZNF300[hs] |
| AMEX60DD001875 | DHX36 |
| AMEX60DDU001023456 | L1RE2[hs] |
| AMEX60DD029864 | RBMS2 |
| AMEX60DDU001024851 | AMEX60DDU001024851 |
| AMEX60DD055677 | LOC108708171[nr] |
| AMEX60DDU001037374 | VMD2[nr] |
| AMEX60DD016854 | LOC115078194[nr]\|ZDHHC21[hs] |
| AMEX60DDU001015468 | AMEX60DDU001015468 |
| AMEX60DD054206 | AMEX60DD054206 |
| AMEX60DD056269 | LOC115093395[nr]\|H2BC13[hs] |
| AMEX60DD049896 | PGAP2 |
| AMEX60DD010776 | AMEX60DD010776 |
| AMEX60DD017442 | AMEX60DD017442 |
| AMEX60DD038248 | VWC2 |
| AMEX60DD029133 | LOC115643690[nr] |
| AMEX60DDU001019004 | AMEX60DDU001019004 |
| AMEX60DD001385 | CUNH2ORF42[nr]\|C2ORF42[hs] |
| AMEX60DD003347 | MAN2A2 |
| AMEX60DD005747 | AMEX60DD005747 |
| AMEX60DD031914 | FBXW9 |
| AMEX60DDU001002493 | AMEX60DDU001002493 |
| AMEX60DD029932 | DPX16_9931[nr] |
| AMEX60DDU001003696 | DRD2 |
| AMEX60DDU001013287 | AMEX60DDU001013287 |
| AMEX60DD008689 | AMEX60DD008689 |
| AMEX60DD030263 | ZMAT2 |
| AMEX60DD028257 | BCKDK |
| AMEX60DD013691 | LOC100091920[nr]\|MFSD14A[hs] |
| AMEX60DD006170 | LOC100085192[nr]\|CYRIB[hs] |
| AMEX60DD032127 | MRI1 |
| AMEX60DD011962 | LRRC57 |
| AMEX60DD010075 | ACLY |
| AMEX60DD026575 | AMEX60DD026575 |
| AMEX60DD050352 | USP20 |
| AMEX60DD014281 | AMEX60DD014281 |
| AMEX60DD037505 | RAP2C.S[nr]\|RAP2C[hs] |
| AMEX60DDU001015116 | XELAEV_18000510MG[nr] |
| AMEX60DD033907 | AMEX60DD033907 |

| | |
|---|---|
| AMEX60DDU001007672 | AMEX60DDU001007672 |
| AMEX60DDU001003724 | AMEX60DDU001003724 |
| AMEX60DD056283 | DPX16_21124[nr] |
| AMEX60DD034111 | AMEX60DD034111 |
| AMEX60DD050368 | PRDM12 |
| AMEX60DD038642 | LOC115084904[nr] |
| AMEX60DD004190 | MRPL46 |
| AMEX60DD047292 | LOC115092574[nr]\|IFNGR2[hs] |
| AMEX60DD025841 | POLR3E |
| AMEX60DD007094 | LOC102349434[nr]\|TRIM7[hs] |
| AMEX60DD005574 | PHACTR4 |
| AMEX60DD003557 | MEX3B |
| AMEX60DDU001005418 | SEMA3F |
| AMEX60DDU001034350 | AMEX60DDU001034350 |
| AMEX60DD034957 | LOC114552212[nr] |
| AMEX60DD033978 | CNR1 |
| AMEX60DD023005 | FAM13B |
| AMEX60DD006506 | TTLL1 |
| AMEX60DD005625 | LOC106531958[nr]\|TRNP1[hs] |
| AMEX60DD003560 | EFL1 |
| AMEX60DD044817 | ABHD18 |
| AMEX60DD019797 | LURAP1 |
| AMEX60DD041275 | AMEX60DD041275 |
| AMEX60DD000464 | YWHAH[nr] |
| AMEX60DD033177 | MYCN |
| AMEX60DDU001008090 | AMEX60DDU001008090 |
| AMEX60DDU001040086 | AMEX60DDU001040086 |
| AMEX60DD052936 | LOC115459324[nr]\|LZTS2[hs] |
| AMEX60DDU001002405 | AMEX60DDU001002405 |
| AMEX60DDU001040910 | AMEX60DDU001040910 |
| AMEX60DD030670 | STX8 |
| AMEX60DD048371 | TFG |
| AMEX60DD051282 | TMEM88B[nr] |
| AMEX60DD056735 | ZNF180[nr]\|ZNF182[hs] |
| AMEX60DD047281 | AMEX60DD047281 |
| AMEX60DDU001040424 | LOC115426258[nr]\|HARBI1[hs] |
| AMEX60DD025508 | HUWE1 |
| AMEX60DDU001006539 | AMEX60DDU001006539 |
| AMEX60DD000465 | DEPDC5 |
| AMEX60DD044252 | CISD2.L[nr]\|CISD2[hs] |
| AMEX60DD000786 | AMEX60DD000786 |
| AMEX60DD001955 | LOC108799018[nr]\|VWA5A[hs] |
| AMEX60DDU001017495 | LOC114595149[nr]\|NAG13[hs] |
| AMEX60DD056684 | AMEX60DD056684 |
| AMEX60DDU001013642 | AMEX60DDU001013642 |

| | |
|---|---|
| AMEX60DDU001041156 | AMEX60DDU001041156 |
| AMEX60DD004282 | MINAR1 |
| AMEX60DD023387 | LOC103541916[nr]\|KBTBD12[hs] |
| AMEX60DD014067 | PEX11G |
| AMEX60DD049098 | ENOX1 |
| AMEX60DD035370 | AMEX60DD035370 |
| AMEX60DD028338 | LOC115094177[nr]\|DUSP14[hs] |
| AMEX60DD009861 | GFAP |
| AMEX60DD007370 | MED19 |
| AMEX60DD049466 | GRIA4 |
| AMEX60DDU001009972 | AMEX60DDU001009972 |
| AMEX60DD008601 | LOC113407086[nr]\|CPNE8[hs] |
| AMEX60DD026800 | GPR162 |
| AMEX60DD001443 | HNRNPL[nr] |
| AMEX60DDU001039351 | VMD2[nr] |
| AMEX60DD035292 | MRE11.L[nr]\|MRE11[hs] |
| AMEX60DD051870 | AMEX60DD051870 |
| AMEX60DD029361 | LOC115084802[nr]\|ADAP1[hs] |
| AMEX60DD004067 | CIB2 |
| AMEX60DDU001027329 | AMEX60DDU001027329 |
| AMEX60DDU001037314 | AMEX60DDU001037314 |
| AMEX60DD010065 | NKIRAS2 |
| AMEX60DD049840 | TPBGL |
| AMEX60DD019763 | CYP4B1[hs] |
| AMEX60DD035782 | LOC115083494[nr]\|HARBI1[hs] |
| AMEX60DD033155 | CYRIA[hs] |
| AMEX60DD018953 | AMEX60DD018953 |
| AMEX60DD037104 | AMEX60DD037104 |
| AMEX60DD023490 | NDUFAF3 |
| AMEX60DD040111 | RBM12B |
| AMEX60DD032652 | CRMP1 |
| AMEX60DDU001036926 | LOC102352108[nr] |
| AMEX60DD027476 | TSNAX |
| AMEX60DD029716 | HERC4 |
| AMEX60DDU001021497 | PARPI_0031365[nr] |
| AMEX60DDU001012549 | AMEX60DDU001012549 |
| AMEX60DD043352 | LOC115472519[nr] |
| AMEX60DDU001038796 | AMEX60DDU001038796 |
| AMEX60DDU001003609 | AMEX60DDU001003609 |
| AMEX60DD004226 | LOC108711497[nr]\|SLC24A1[hs] |
| AMEX60DD013965 | AMEX60DD013965 |
| AMEX60DD018411 | ATF6 |
| AMEX60DD054723 | AMEX60DD054723 |
| AMEX60DDU001015499 | LOC109110470[nr] |
| AMEX60DD018779 | AMEX60DD018779 |

| | |
| --- | --- |
| AMEX60DDU001016884 | AMEX60DDU001016884 |
| AMEX60DD043802 | HOPX |
| AMEX60DDU001010416 | AMEX60DDU001010416 |
| AMEX60DD036534 | LOC115086658[nr]\|CUL9[hs] |
| AMEX60DDU001018848 | LOC111946802[nr] |
| AMEX60DD010445 | LOC103164661[nr]\|TRIM39[hs] |
| AMEX60DDU001036378 | AMEX60DDU001036378 |
| AMEX60DD020936 | EARS2 |
| AMEX60DD034518 | FAM120B |
| AMEX60DD026138 | MGC64513.L[nr]\|REG4[hs] |
| AMEX60DD024344 | AMEX60DD024344 |
| AMEX60DD034790 | NKAIN2 |
| AMEX60DD031313 | FAAP100 |
| AMEX60DD053740 | PIH1D2 |
| AMEX60DDU001030066 | AMEX60DDU001030066 |
| AMEX60DD021278 | DLEC1 |
| AMEX60DD047176 | PSMG1 |
| AMEX60DDU001035574 | TRMT9B[nr] |
| AMEX60DD048470 | MONAX_5E045498[nr]\|PHEX[hs] |
| AMEX60DD050456 | RALGDS[nr] |
| AMEX60DDU001004564 | AMEX60DDU001004564 |
| AMEX60DD010436 | LOC115458831[nr]\|TRIM39-RPP21[hs] |
| AMEX60DD056043 | HACD2 |
| AMEX60DDU001022793 | AMEX60DDU001022793 |
| AMEX60DDU001017210 | AMEX60DDU001017210 |
| AMEX60DD042160 | MIER3 |
| AMEX60DD005601 | WASF2 |
| AMEX60DD040541 | AMEX60DD040541 |
| AMEX60DD049811 | LOC115091842[nr]\|NEU3[hs] |
| AMEX60DDU001035287 | AMEX60DDU001035287 |
| AMEX60DDU001003056 | AMEX60DDU001003056 |
| AMEX60DDU001038085 | AMEX60DDU001038085 |
| AMEX60DD003898 | AMEX60DD003898 |
| AMEX60DD005543 | LOC115480651[nr]\|MBOAT2[hs] |
| AMEX60DD008374 | HSP90B1 |
| AMEX60DDU001012053 | AMEX60DDU001012053 |
| AMEX60DDU001025054 | GSONMT00006483001[nr] |
| AMEX60DD036055 | INTS7 |
| AMEX60DD045146 | GRIA2[nr] |
| AMEX60DD011408 | BDKRB2 |
| AMEX60DD031350 | NPTX1 |
| AMEX60DD007418 | CADPS2 |
| AMEX60DD004975 | LUZP2 |
| AMEX60DD027464 | ZNFX1 |
| AMEX60DD029802 | GCAT |

| | |
|---|---|
| AMEX60DD014691 | LOC115479778[nr] |
| AMEX60DD033412 | CSMD1 |
| AMEX60DD056427 | LOC115458671[nr]\|STK11IP[hs] |
| AMEX60DDU001004045 | AMEX60DDU001004045 |
| AMEX60DD012280 | LOC115457860[nr]\|RIPK4[hs] |
| AMEX60DD036933 | EFNB1 |
| AMEX60DD009661 | ARHGAP27 |
| AMEX60DD043905 | SPP1[nr] |
| AMEX60DD014810 | GON4L[nr]\|DKFZP761I241[hs] |
| AMEX60DD017055 | ZNF276 |
| AMEX60DDU001005394 | AMEX60DDU001005394 |
| AMEX60DDU001009216 | AMEX60DDU001009216 |
| AMEX60DD007627 | PARPI_0011894[nr]\|RPS16[hs] |
| AMEX60DD046311 | ZCCHC3[hs] |
| AMEX60DDU001015450 | DXO[nr] |
| AMEX60DD024933 | LOC115096856[nr]\|COQ8A[hs] |
| AMEX60DD015282 | NUDT7 |
| AMEX60DD043916 | AMEX60DD043916 |
| AMEX60DDU001035475 | AMEX60DDU001035475 |
| AMEX60DD040424 | AMEX60DD040424 |
| AMEX60DD033164 | DR999_PMT02260[nr] |
| AMEX60DDU001006321 | AMEX60DDU001006321 |
| AMEX60DD052985 | WBP1L.S[nr]\|WBP1L[hs] |
| AMEX60DD056505 | LOC114763647[nr]\|ZNF658[hs] |
| AMEX60DDU001038134 | LOC115460730[nr]\|NAG13[hs] |
| AMEX60DDU001031087 | AMEX60DDU001031087 |
| AMEX60DD001267 | RNF181 |
| AMEX60DD052666 | LOC102573417[nr] |
| AMEX60DDU001029762 | AMEX60DDU001029762 |
| AMEX60DD052265 | AMEX60DD052265 |
| AMEX60DD029378 | EIF3D |
| AMEX60DD037934 | METTL18 |
| AMEX60DD051442 | CHD5 |
| AMEX60DD012040 | AMEX60DD012040 |
| AMEX60DDU001025144 | LOC115108710[nr] |
| AMEX60DD028952 | CAMLG |
| AMEX60DDU001010554 | LOC107123156[nr] |
| AMEX60DD002462 | ERLIN2 |
| AMEX60DD043147 | DR999_PMT00895[nr]\|FAM189A2[hs] |
| AMEX60DD043716 | SHROOM3 |
| AMEX60DDU001020057 | AMEX60DDU001020057 |
| AMEX60DD052684 | CFAP46 |
| AMEX60DD045533 | SRD5A3 |
| AMEX60DD043665 | GRSF1[hs] |
| AMEX60DD020585 | AMEX60DD020585 |

| | |
|---|---|
| AMEX60DD011497 | FERMT2 |
| AMEX60DD000848 | HPS4 |
| AMEX60DD011499 | RMDN3 |
| AMEX60DD011138 | PELI2 |
| AMEX60DD053883 | TMEM25 |
| AMEX60DD005549 | AMEX60DD005549 |
| AMEX60DD010649 | AMEX60DD010649 |
| AMEX60DD054302 | ASL |
| AMEX60DD008575 | DENND2D |
| AMEX60DD012401 | LOC104535489[nr]\|ZNF177[hs] |
| AMEX60DDU001041677 | AMEX60DDU001041677 |
| AMEX60DD039173 | SMIM13 |
| AMEX60DDU001016969 | AMEX60DDU001016969 |
| AMEX60DD051670 | AMEX60DD051670 |
| AMEX60DD053890 | UBE4A |
| AMEX60DD000448 | SPECC1L |
| AMEX60DD006556 | BTBD11 |
| AMEX60DD000669 | PARPI_0014250[nr]\|PPTC7[hs] |
| AMEX60DD010007 | EZH1 |
| AMEX60DD044859 | SPRY1[hs] |
| AMEX60DD003493 | AMEX60DD003493 |
| AMEX60DDU001001854 | LOC114150198[nr] |
| AMEX60DD050801 | AMEX60DD050801 |
| AMEX60DD008798 | LOC104554750[nr]\|SRPK1[hs] |
| AMEX60DD003149 | PCYT1A |
| AMEX60DD041119 | LOC115561610[nr] |
| AMEX60DD010573 | LOC115468251[nr]\|TRIM39[hs] |
| AMEX60DD025952 | TOM1L2 |
| AMEX60DD050591 | AMEX60DD050591 |
| AMEX60DD053866 | HYOU1 |
| AMEX60DDU001016494 | LOC102461666[nr] |
| AMEX60DD012906 | BCL6B[nr]\|BCL6[hs] |
| AMEX60DD024062 | PPM1M |
| AMEX60DD051495 | SH2D5 |
| AMEX60DD048229 | GLRA2 |
| AMEX60DDU001022431 | AMEX60DDU001022431 |
| AMEX60DD002518 | PLPBP |
| AMEX60DD042676 | PPIP5K2 |
| AMEX60DD002868 | ANK1 |
| AMEX60DD056189 | ERCC3 |
| AMEX60DD046632 | AMEX60DD046632 |
| AMEX60DD023463 | XPC |
| AMEX60DD011067 | AKT1 |
| AMEX60DD003283 | PTPN5 |
| AMEX60DDU001041631 | AMEX60DDU001041631 |

| | |
|---|---|
| AMEX60DD047033 | LOC115076619[nr]\|QRSL1[hs] |
| AMEX60DDU001038543 | ROHU_019343[nr] |
| AMEX60DD038761 | FASTKD3 |
| AMEX60DD020895 | CACNG3 |
| AMEX60DD025674 | AMEX60DD025674 |
| AMEX60DD019011 | CYR61[nr]\|CCN1[hs] |
| AMEX60DDU001039475 | AMEX60DDU001039475 |
| AMEX60DD019496 | PRKAA2 |
| AMEX60DDU001000150 | LOC115100255[nr] |
| AMEX60DD023513 | SEC13[hs] |
| AMEX60DD003847 | ZNF609 |
| AMEX60DD003899 | AMEX60DD003899 |
| AMEX60DD047479 | AMEX60DD047479 |
| AMEX60DD046190 | RNF24 |
| AMEX60DD034453 | MRPS5 |
| AMEX60DDU001004120 | LOC100127800[nr] |
| AMEX60DD035056 | HNRNPLL |
| AMEX60DD045503 | LOC115083420[nr]\|PAICS[hs] |
| AMEX60DD024262 | BSN |
| AMEX60DD024205 | MST1R |
| AMEX60DD056047 | E1301_TTI005140[nr] |
| AMEX60DD010361 | SH3BP5L |
| AMEX60DD024260 | USP4 |
| AMEX60DDU001024047 | OLFM1 |
| AMEX60DD006016 | LOC103179599[nr]\|RIMS3[hs] |
| AMEX60DD041528 | LOC102358238[nr]\|CCL19[hs] |
| AMEX60DDU001002467 | AMEX60DDU001002467 |
| AMEX60DD034734 | DR999_PMT18488[nr]\|HDDC2[hs] |
| AMEX60DD045881 | NSG1 |
| AMEX60DD012800 | KCTD11 |
| AMEX60DD033653 | LOC115457731[nr]\|SERP1[hs] |
| AMEX60DD011091 | EIF5 |
| AMEX60DD041840 | PDZD2 |
| AMEX60DD041809 | ND4 |
| AMEX60DDU001026086 | AMEX60DDU001026086 |
| AMEX60DD006632 | AMEX60DD006632 |
| AMEX60DD022393 | SGCE |
| AMEX60DD027389 | TSHZ2 |
| AMEX60DDU001030813 | AMEX60DDU001030813 |
| AMEX60DDU001014846 | AMEX60DDU001014846 |
| AMEX60DD039650 | AMEX60DD039650 |
| AMEX60DD010155 | WIPF2 |
| AMEX60DD004059 | AMEX60DD004059 |
| AMEX60DDU001000332 | VAMP1 |
| AMEX60DDU001002572 | AMEX60DDU001002572 |

| | |
| --- | --- |
| AMEX60DDU001038327 | AMEX60DDU001038327 |
| AMEX60DD038777 | AMEX60DD038777 |
| AMEX60DDU001014785 | LOC114656580[nr] |
| AMEX60DD009771 | AMEX60DD009771 |
| AMEX60DD054652 | TUBD1 |
| AMEX60DD016911 | DCAF8 |
| AMEX60DD054974 | TRAK2 |
| AMEX60DD027910 | DR999_PMT11065[nr] |
| AMEX60DD025465 | GPR173 |
| AMEX60DD007884 | CPT1B[nr]\|CHKB-CPT1B[hs] |
| AMEX60DD046197 | AMEX60DD046197 |
| AMEX60DD053618 | KIRREL3 |
| AMEX60DD042864 | SNX2 |
| AMEX60DDU001034880 | AMEX60DDU001034880 |
| AMEX60DD053179 | CCDC186 |
| AMEX60DD036189 | DEGS1[nr]\|FBXO28[hs] |
| AMEX60DD047861 | MAP4K4 |
| AMEX60DDU001028498 | PARPI_0011318[nr] |
| AMEX60DDU001010727 | AMEX60DDU001010727 |
| AMEX60DD003787 | THSD4 |
| AMEX60DD001248 | LOC100563753[nr]\|MARCHF5[hs] |
| AMEX60DDU001019906 | AMEX60DDU001019906 |
| AMEX60DD039059 | AMEX60DD039059 |
| AMEX60DD035136 | HDAC2.L[nr]\|HDAC2[hs] |
| AMEX60DD001343 | TMED4 |
| AMEX60DD017182 | KIAA0513 |
| AMEX60DD010426 | LOC115468252[nr]\|TRIM39-RPP21[hs] |
| AMEX60DD043584 | SARAF.S[nr]\|SARAF[hs] |
| AMEX60DD022239 | FAM133B |
| AMEX60DD056583 | AMEX60DD056583 |
| AMEX60DDU001013445 | PTPRO |
| AMEX60DDU001038396 | AMEX60DDU001038396 |
| AMEX60DD026277 | LOC115094273[nr]\|ZNF7[hs] |
| AMEX60DD044791 | NDST4 |
| AMEX60DDU001004226 | AMEX60DDU001004226 |
| AMEX60DD020900 | CADR_000023956[nr]\|RBBP6[hs] |
| AMEX60DD046679 | LOC113143990[nr]\|NANOS1[hs] |
| AMEX60DD039853 | COPS5 |
| AMEX60DDU001000410 | AMEX60DDU001000410 |
| AMEX60DDU001028986 | LOC114569086[nr] |
| AMEX60DD038634 | H920_14123[nr] |
| AMEX60DD013798 | LOC107120597[nr] |
| AMEX60DD043768 | XPA |
| AMEX60DD050056 | YBX1[nr]\|RCNSEP1[hs] |
| AMEX60DD048258 | RASA3 |

| | |
| --- | --- |
| AMEX60DD014002 | CERS1 |
| AMEX60DD009650 | AMEX60DD009650 |
| AMEX60DDU001007131 | AMEX60DDU001007131 |
| AMEX60DD026327 | ZNF572[nr]\|ZNF415[hs] |
| AMEX60DD015623 | LRRC36 |
| AMEX60DD051019 | AMEX60DD051019 |
| AMEX60DD009668 | ZNF281 |
| AMEX60DD017345 | TMEM143 |
| AMEX60DD053718 | BCO2 |
| AMEX60DD024913 | AMEX60DD024913 |
| AMEX60DD004597 | TMEM258 |
| AMEX60DD040454 | TMEM65 |
| AMEX60DD042904 | NORA[nr]\|PHAX[hs] |
| AMEX60DDU001018206 | AMEX60DDU001018206 |
| AMEX60DD050616 | TRAF1 |
| AMEX60DD001957 | GYG1 |
| AMEX60DD025163 | VPS51 |
| AMEX60DDU001004792 | AMEX60DDU001004792 |
| AMEX60DD027231 | DR999_PMT12402[nr]\|FAM217B[hs] |
| AMEX60DDU001005076 | NRIP1[hs] |
| AMEX60DD028390 | LOC114582528[nr]\|SULT1A2[hs] |
| AMEX60DD005986 | LOC115073155[nr]\|GJB5[hs] |
| AMEX60DD026930 | LOC104480054[nr]\|ADRM1[hs] |
| AMEX60DD007738 | AMEX60DD007738 |
| AMEX60DD056093 | SEC22A |
| AMEX60DD051657 | LOC108703982[nr] |
| AMEX60DD009719 | STRADA |
| AMEX60DDU001023079 | AMEX60DDU001023079 |
| AMEX60DD054666 | YPEL2 |
| AMEX60DD025150 | LOC114653541[nr]\|ACTR2[hs] |
| AMEX60DD022573 | ACAD11 |
| AMEX60DD011098 | LOC104566179[nr]\|LBH[hs] |
| AMEX60DD040120 | LOC112983002[nr]\|RNF41[hs] |
| AMEX60DDU001012834 | AMEX60DDU001012834 |
| AMEX60DD020971 | CDK16[nr]\|CDK17[hs] |
| AMEX60DD017174 | SLC7A5[nr] |
| AMEX60DD006038 | EOD39_8906[nr] |
| AMEX60DD003275 | LOC115468296[nr]\|TRIM26[hs] |
| AMEX60DD051094 | PLOD1 |
| AMEX60DD039755 | ASZ78_000446[nr]\|RPS8[hs] |
| AMEX60DD031133 | PSMD12 |
| AMEX60DD009199 | PSMA5 |
| AMEX60DD055982 | NCKAP5 |
| AMEX60DD040721 | KIFC2[nr]\|KIFC3[hs] |
| AMEX60DD001743 | LRRC31 |

| | |
|---|---|
| AMEX60DD052826 | LOC108696166[nr]\|ZFYVE27[hs] |
| AMEX60DDU001005930 | AMEX60DDU001005930 |
| AMEX60DD054104 | HEATR6 |
| AMEX60DD006305 | AMEX60DD006305 |
| AMEX60DD001698 | DLG1 |
| AMEX60DD043038 | HABP4 |
| AMEX60DD024395 | CLIP3 |
| AMEX60DDU001035915 | D4764_09G0009570[nr] |
| AMEX60DD010430 | LOC115468254[nr]\|TRIM39[hs] |
| AMEX60DD002612 | N/A |
| AMEX60DD049104 | AMEX60DD049104 |
| AMEX60DD003193 | AMEX60DD003193 |
| AMEX60DD036819 | SERPINH1 |
| AMEX60DD041096 | AMEX60DD041096 |
| AMEX60DD043482 | MPDZ |
| AMEX60DD021445 | SOCS1 |
| AMEX60DDU001042170 | ZNF432[nr]\|ZNF268[hs] |
| AMEX60DD016464 | U2AF2 |
| AMEX60DDU001012469 | AMEX60DDU001012469 |
| AMEX60DD000591 | PITPNM2[hs] |
| AMEX60DDU001030400 | ADIPOR2.S[nr]\|ADIPOR2[hs] |
| AMEX60DD036264 | LIN9 |
| AMEX60DD005865 | AMEX60DD005865 |
| AMEX60DD008909 | RHOC[nr] |
| AMEX60DD044961 | GAB1 |
| AMEX60DD055062 | FASTKD2 |
| AMEX60DD033702 | AMEX60DD033702 |
| AMEX60DDU001010483 | AMEX60DDU001010483 |
| AMEX60DDU001004699 | AMEX60DDU001004699 |
| AMEX60DDU001002401 | AMEX60DDU001002401 |
| AMEX60DDU001012937 | AMEX60DDU001012937 |
| AMEX60DDU001008195 | AMEX60DDU001008195 |
| AMEX60DD040477 | SQLE |
| AMEX60DDU001019292 | AMEX60DDU001019292 |
| AMEX60DD024464 | TMEM91[nr]\|SYNDIG1[hs] |
| AMEX60DD053867 | EOD39_19957[nr]\|SLC37A4[hs] |
| AMEX60DD000531 | AMEX60DD000531 |
| AMEX60DDU001021608 | AMEX60DDU001021608 |
| AMEX60DD038205 | AMEX60DD038205 |
| AMEX60DDU001007602 | LOC108698892[nr]\|ERV3-2[hs] |
| AMEX60DD052708 | PPP2R2D |
| AMEX60DD019077 | GTF2B |
| AMEX60DD003624 | AMEX60DD003624 |
| AMEX60DDU001026535 | LOC114595149[nr] |
| AMEX60DD000598 | HIP1R |

| | |
|---|---|
| AMEX60DD053879 | IFT46 |
| AMEX60DD014590 | CERS2[hs] |
| AMEX60DD024231 | DV515_00009683[nr] |
| AMEX60DD001669 | AMEX60DD001669 |
| AMEX60DD046910 | AV530_012428[nr]\|CSTB[hs] |
| AMEX60DD032746 | ADCY3 |
| AMEX60DD029543 | AMEX60DD029543 |
| AMEX60DD035841 | LOC115456989[nr] |
| AMEX60DDU001014793 | AMEX60DDU001014793 |
| AMEX60DD042098 | LOC102558867[nr]\|GZMA[hs] |
| AMEX60DD008889 | LOC106541085[nr]\|CYP2A6[hs] |
| AMEX60DDU001011625 | AMEX60DDU001011625 |
| AMEX60DD025380 | AMEX60DD025380 |
| AMEX60DDU001031218 | SHD[nr]\|SHF[hs] |
| AMEX60DD008766 | ANKS1A |
| AMEX60DD046567 | LOC106594385[nr]\|LOC90346[hs] |
| AMEX60DD027297 | LOC115097178[nr]\|PPP4R1L[hs] |
| AMEX60DD018001 | LOC115475484[nr]\|IRGC[hs] |
| AMEX60DD053354 | GPR26 |
| AMEX60DD029675 | DIP2B |
| AMEX60DDU001010782 | AMEX60DDU001010782 |
| AMEX60DD011652 | VPS16 |
| AMEX60DD005261 | EOD39_12202[nr]\|DGKI[hs] |
| AMEX60DDU001016984 | AMEX60DDU001016984 |
| AMEX60DD046971 | ATP6V1A.S[nr] |
| AMEX60DD031262 | SDK2 |
| AMEX60DD001575 | TMEM212 |
| AMEX60DD030001 | D4764_14G0004430[nr] |
| AMEX60DD033726 | PGM3 |
| AMEX60DD034724 | HINT3 |
| AMEX60DD003770 | DTWD1 |
| AMEX60DDU001034755 | D9C73_028124[nr] |
| AMEX60DD038004 | LOC115084722[nr]\|THAP6[hs] |
| AMEX60DDU001001917 | AMEX60DDU001001917 |
| AMEX60DD051554 | LOC115458857[nr] |
| AMEX60DD004070 | TBC1D2B |
| AMEX60DD048032 | UXS1 |
| AMEX60DDU001013372 | AMEX60DDU001013372 |
| AMEX60DD042903 | ALDH7A1 |
| AMEX60DD054892 | TSR1[hs] |
| AMEX60DD052509 | LOC115470128[nr]\|IFIT5[hs] |
| AMEX60DD028279 | ORAI3[nr]\|ORAI2[hs] |
| AMEX60DD007598 | NAV3 |
| AMEX60DD009557 | TGM1 |
| AMEX60DDU001039029 | AMEX60DDU001039029 |

| | |
| --- | --- |
| AMEX60DD046980 | ZDHHC23 |
| AMEX60DD056187 | BIN1 |
| AMEX60DD047089 | ACP6 |
| AMEX60DD025369 | AMEX60DD025369 |
| AMEX60DD000738 | AMEX60DD000738 |
| AMEX60DD029918 | AMEX60DD029918 |
| AMEX60DD048403 | PDK3 |
| AMEX60DD038003 | LSM5 |
| AMEX60DD042705 | FBXL17 |
| AMEX60DD009767 | ARF1 |
| AMEX60DD010777 | AMEX60DD010777 |
| AMEX60DD012078 | LOC113148387[nr]\|PSEN1[hs] |
| AMEX60DDU001041831 | SLC26A4[nr] |
| AMEX60DD007557 | CERK |
| AMEX60DD048283 | MCF2L |
| AMEX60DD025842 | CDR2 |
| AMEX60DD040959 | ZNF432[nr]\|PRDM9[hs] |
| AMEX60DDU001031888 | LOC115388170[nr] |
| AMEX60DD039398 | RNMT |
| AMEX60DD003645 | POLR2M |
| AMEX60DD050130 | LOC114595135[nr]\|ZNF850[hs] |
| AMEX60DD055984 | LYPD1 |
| AMEX60DDU001027106 | AMEX60DDU001027106 |
| AMEX60DD054267 | LOC115482601[nr]\|CLDN4[hs] |
| AMEX60DD053971 | LOC108801050[nr]\|NXPE1[hs] |
| AMEX60DD045167 | FNIP2[nr] |
| AMEX60DDU001038417 | LOC115477527[nr]\|ACOT1[hs] |
| AMEX60DD011243 | AMEX60DD011243 |
| AMEX60DD045985 | NOP14 |
| AMEX60DD052422 | DRGX |
| AMEX60DD018852 | AMEX60DD018852 |
| AMEX60DDU001013584 | LOC104467741[nr]\|FGD1[hs] |
| AMEX60DD051755 | PDLIM1 |
| AMEX60DD018070 | ERF |
| AMEX60DD013176 | AP4M1 |
| AMEX60DDU001023885 | ROHU_000188[nr]\|NYNRIN[hs] |
| AMEX60DD033959 | UBE2J1[nr] |
| AMEX60DD024438 | PSMD8 |
| AMEX60DDU001001295 | GDPD5 |
| AMEX60DD027472 | LOC113071349[nr]\|SNRPN[hs] |
| AMEX60DD000050 | BRI3BP |
| AMEX60DDU001005195 | ME3 |
| AMEX60DD029863 | PARPI_0014898[nr] |
| AMEX60DD048361 | LLAP_7843[nr]\|TXNL4B[hs] |
| AMEX60DDU001009773 | AMEX60DDU001009773 |

| | |
|---|---|
| AMEX60DD007881 | CPT1B |
| AMEX60DDU001023987 | AMEX60DDU001023987 |
| AMEX60DDU001029399 | PARPI_0016243[nr] |
| AMEX60DDU001011072 | AMEX60DDU001011072 |
| AMEX60DDU001026894 | AMEX60DDU001026894 |
| AMEX60DDU001012487 | AMEX60DDU001012487 |
| AMEX60DD002656 | GPR17 |
| AMEX60DDU001035548 | AMEX60DDU001035548 |
| AMEX60DDU001002651 | PEX5L |
| AMEX60DDU001002459 | LOC115457606[nr]\|CAPN5[hs] |
| AMEX60DD030103 | LOC115080019[nr]\|SLC36A1[hs] |
| AMEX60DD036533 | DNPH1 |
| AMEX60DD045663 | RFC1 |
| AMEX60DD019166 | BCAR3 |
| AMEX60DDU001028003 | AMEX60DDU001028003 |
| AMEX60DD000661 | LOC104926370[nr]\|UBE2G1[hs] |
| AMEX60DD005962 | TMEM35B |
| AMEX60DDU001030246 | ROHU_037325[nr]\|NYNRIN[hs] |
| AMEX60DD029125 | PLBD1 |
| AMEX60DDU001023597 | AMEX60DDU001023597 |
| AMEX60DDU001021828 | AMEX60DDU001021828 |
| AMEX60DDU001001273 | Y1Q_0006747[nr] |
| AMEX60DD007923 | TYMP |
| AMEX60DD007550 | AMEX60DD007550 |
| AMEX60DD056454 | LOC108803380[nr] |
| AMEX60DD012658 | AB205_0062080[nr] |
| AMEX60DD000611 | LOC115100635[nr] |
| AMEX60DD016257 | RIC8A |
| AMEX60DD037310 | MTM1 |
| AMEX60DDU001032188 | AMEX60DDU001032188 |
| AMEX60DDU001031088 | AMEX60DDU001031088 |
| AMEX60DDU001029215 | ROHU_019343[nr]\|ENV[hs] |
| AMEX60DD016039 | AMEX60DD016039 |
| AMEX60DD018334 | AMEX60DD018334 |
| AMEX60DD025750 | AMEX60DD025750 |
| AMEX60DD037720 | AMEX60DD037720 |
| AMEX60DD039300 | AMEX60DD039300 |
| AMEX60DD037144 | ATG4A |
| AMEX60DD015961 | AMEX60DD015961 |
| AMEX60DD051792 | VPS26A |
| AMEX60DD045037 | MAB21L2 |
| AMEX60DD008759 | H355_017112[nr]\|SNRPC[hs] |
| AMEX60DD051121 | AMEX60DD051121 |
| AMEX60DD000614 | CLIP1 |
| AMEX60DD032417 | AMEX60DD032417 |

| | |
|---|---|
| AMEX60DDU001031438 | AMEX60DDU001031438 |
| AMEX60DDU001032776 | AMEX60DDU001032776 |
| AMEX60DDU001013047 | PRDM7[nr]\|PRDM9[hs] |
| AMEX60DD009071 | PIK3C2B |
| AMEX60DD038131 | UPP1.L[nr]\|UPP1[hs] |
| AMEX60DD014763 | MINDY1 |
| AMEX60DD031033 | CUNH17ORF67[nr]\|C17ORF67[hs] |
| AMEX60DD004817 | LOC108698892[nr] |
| AMEX60DD005245 | PARPI_0005996[nr]\|SLC35C1[hs] |
| AMEX60DD005757 | LUZP1 |
| AMEX60DDU001026588 | FAM131B |
| AMEX60DD030947 | TMEM104 |
| AMEX60DD000762 | MYO1H |
| AMEX60DD019430 | HOOK1 |
| AMEX60DD016088 | AMEX60DD016088 |
| AMEX60DDU001004533 | LOC106530712[nr] |
| AMEX60DD042657 | AMEX60DD042657 |
| AMEX60DDU001007427 | LOC109196960[nr] |
| AMEX60DDU001000011 | AMEX60DDU001000011 |
| AMEX60DD053473 | D9C73_028124[nr] |
| AMEX60DD018899 | AMEX60DD018899 |
| AMEX60DD041566 | AMEX60DD041566 |
| AMEX60DDU001038518 | AMEX60DDU001038518 |
| AMEX60DD025635 | TAZ |
| AMEX60DD011503 | CCDC32 |
| AMEX60DD000133 | UFD1 |
| AMEX60DDU001037506 | LOC115097463[nr] |
| AMEX60DD014010 | KLF2[nr] |
| AMEX60DD042471 | ZFYVE16[nr] |
| AMEX60DDU001022612 | AMEX60DDU001022612 |
| AMEX60DD026765 | EMG1[nr] |
| AMEX60DD018939 | LOC115081673[nr]\|IFI44L[hs] |
| AMEX60DD005673 | THDL17.L[nr]\|UMOD[hs] |
| AMEX60DD051197 | SAMD11 |
| AMEX60DD023868 | ABHD6 |
| AMEX60DD034033 | AMEX60DD034033 |
| AMEX60DD007364 | CLP1 |
| AMEX60DD028321 | ZG16 |
| AMEX60DD046281 | SPR |
| AMEX60DD048296 | AMEX60DD048296 |
| AMEX60DD050582 | LOC115096830[nr] |
| AMEX60DD006510 | ARFGAP3 |
| AMEX60DD041838 | AMEX60DD041838 |
| AMEX60DD002443 | LOC104168230[nr]\|PIK3CB[hs] |
| AMEX60DDU001004095 | LOC115075634[nr] |

| | |
| --- | --- |
| AMEX60DD023547 | ROHU_007131[nr] |
| AMEX60DD039192 | ROHU_007131[nr] |
| AMEX60DD033585 | XELAEV_18020369MG[nr] |
| AMEX60DDU001021443 | MLP[nr] |
| AMEX60DD032936 | SLC25A27.L[nr]\|SLC25A27[hs] |
| AMEX60DDU001003881 | LOC115384260[nr] |
| AMEX60DD026276 | LOC115094265[nr]\|ZNF677[hs] |
| AMEX60DDU001041983 | AMEX60DDU001041983 |
| AMEX60DD048732 | SLITRK1 |
| AMEX60DD051289 | LOC115076736[nr] |
| AMEX60DDU001016340 | VMD2[nr] |
| AMEX60DD029472 | AMEX60DD029472 |
| AMEX60DD047023 | AMEX60DD047023 |
| AMEX60DD037122 | AMEX60DD037122 |
| AMEX60DDU001035280 | AMEX60DDU001035280 |
| AMEX60DD003396 | SMAD6 |
| AMEX60DD055328 | DBR1 |
| AMEX60DD021204 | NUDT1[nr] |
| AMEX60DD036048 | RD3 |
| AMEX60DD042333 | SDHAF1[nr] |
| AMEX60DD029963 | LOC108918534[nr]\|TUBA1C[hs] |
| AMEX60DD010010 | CNTNAP1 |
| AMEX60DDU001026799 | AMEX60DDU001026799 |
| AMEX60DD038920 | LOC115084727[nr] |
| AMEX60DD033007 | FAM228B[nr] |
| AMEX60DD000575 | SNRNP35 |
| AMEX60DD005000 | PRMT3 |
| AMEX60DDU001035317 | AMEX60DDU001035317 |
| AMEX60DD026010 | AMEX60DD026010 |
| AMEX60DD000195 | CHFR[nr] |
| AMEX60DD051207 | ZMPSTE24 |
| AMEX60DD025046 | AMEX60DD025046 |
| AMEX60DD042627 | CAST |
| AMEX60DDU001015307 | AMEX60DDU001015307 |
| AMEX60DD029767 | MARS1 |
| AMEX60DD027870 | H920_04398[nr] |
| AMEX60DD046106 | PTCD3 |
| AMEX60DD026817 | TPI[nr]\|TPI1[hs] |
| AMEX60DD000340 | CHCHD10 |
| AMEX60DD021485 | GRIN2A |
| AMEX60DD039452 | AMEX60DD039452 |
| AMEX60DD004366 | CHKA.L[nr]\|CHKA[hs] |
| AMEX60DDU001030901 | AMEX60DDU001030901 |
| AMEX60DDU001033895 | SSTR2.L[nr]\|SSTR2[hs] |
| AMEX60DD040010 | SNX16 |

| | |
|---|---|
| AMEX60DD001517 | PSMD2 |
| AMEX60DD051599 | AMEX60DD051599 |
| AMEX60DD028993 | SPOCK1 |
| AMEX60DDU001041078 | AMEX60DDU001041078 |
| AMEX60DD006185 | GALE |
| AMEX60DD050837 | LOC115098164[nr]\|NIBAN2[hs] |
| AMEX60DD003781 | AMEX60DD003781 |
| AMEX60DD031753 | AMEX60DD031753 |
| AMEX60DD049415 | AMEX60DD049415 |
| AMEX60DDU001040466 | AMEX60DDU001040466 |
| AMEX60DD028519 | MMP24 |
| AMEX60DD014442 | ASZ78_006330[nr]\|CSNK1G2[hs] |
| AMEX60DD023148 | RPL29 |
| AMEX60DD053861 | LOC107386469[nr]\|H2AC21[hs] |
| AMEX60DDU001032582 | AMEX60DDU001032582 |
| AMEX60DD053889 | LUC7L3[hs] |
| AMEX60DD051698 | AMEX60DD051698 |
| AMEX60DD015476 | KATNB1 |
| AMEX60DDU001029934 | AMEX60DDU001029934 |
| AMEX60DD008436 | LPCAT4 |
| AMEX60DD034071 | PDSS2 |
| AMEX60DD020315 | LOC113746826[nr]\|LOC105373926[hs] |
| AMEX60DDU001019191 | AMEX60DDU001019191 |
| AMEX60DD050590 | AMEX60DD050590 |
| AMEX60DDU001007359 | LOC115078735[nr]\|HNRNPC[hs] |
| AMEX60DDU001023492 | AMEX60DDU001023492 |
| AMEX60DD011381 | SETD3 |
| AMEX60DD015258 | AB205_0056990[nr] |
| AMEX60DDU001036030 | AMEX60DDU001036030 |
| AMEX60DDU001003170 | AB205_0045360[nr] |
| AMEX60DD022846 | LOC109313653[nr] |
| AMEX60DD005817 | AMEX60DD005817 |
| AMEX60DD039323 | DOK6[nr] |
| AMEX60DD016312 | LOC112545658[nr] |
| AMEX60DDU001011138 | RIMBP2 |
| AMEX60DD023354 | N/A |
| AMEX60DD005650 | DHDDS |
| AMEX60DD029408 | LOC102367500[nr] |
| AMEX60DD030177 | CLGN[nr]\|CANX[hs] |
| AMEX60DDU001003244 | DHCR7 |
| AMEX60DD010203 | PNPO |
| AMEX60DDU001035134 | AMEX60DDU001035134 |
| AMEX60DDU001003800 | AMEX60DDU001003800 |
| AMEX60DD013829 | MAP1S |
| AMEX60DD023763 | DR999_PMT04652[nr]\|SLMAP[hs] |

| | |
|---|---|
| AMEX60DDU001012722 | GSONMT00055939001[nr] |
| AMEX60DDU001005893 | AMEX60DDU001005893 |
| AMEX60DDU001031057 | LOC108698892[nr]\|NYNRIN[hs] |
| AMEX60DD054870 | PIGS |
| AMEX60DD006340 | CNTN1 |
| AMEX60DD010783 | AMEX60DD010783 |
| AMEX60DD012628 | LOC112123228[nr]\|CAMTA2[hs] |
| AMEX60DDU001023646 | AMEX60DDU001023646 |
| AMEX60DD049103 | LOC113407071[nr]\|DGKH[hs] |
| AMEX60DD029456 | AMEX60DD029456 |
| AMEX60DD042552 | AMEX60DD042552 |
| AMEX60DD014534 | ACSBG2 |
| AMEX60DDU001000659 | AMEX60DDU001000659 |
| AMEX60DD022840 | AMEX60DD022840 |
| AMEX60DDU001033922 | AMEX60DDU001033922 |
| AMEX60DDU001013926 | AMEX60DDU001013926 |
| AMEX60DD051122 | AMEX60DD051122 |
| AMEX60DDU001036337 | AMEX60DDU001036337 |
| AMEX60DD027758 | FBXO38 |
| AMEX60DD020799 | MSRB1 |
| AMEX60DD001501 | LOC115082225[nr] |
| AMEX60DD029603 | LOC109141055[nr]\|LOC105377641[hs] |
| AMEX60DD026291 | RHBDL1 |
| AMEX60DD014162 | CRTC1 |
| AMEX60DD042209 | AMEX60DD042209 |
| AMEX60DD045635 | LIMCH1 |
| AMEX60DDU001004733 | UCK2 |
| AMEX60DD038679 | LOC114595149[nr] |
| AMEX60DD004764 | NCL.S[nr]\|NCL[hs] |
| AMEX60DDU001016950 | LOC104526608[nr]\|PHYHIP[hs] |
| AMEX60DD054707 | TLCD3A |
| AMEX60DD031148 | PRKCA |
| AMEX60DDU001040488 | LOC107575093[nr] |
| AMEX60DD046037 | FGFR3 |
| AMEX60DD056071 | AMEX60DD056071 |
| AMEX60DDU001017783 | LOC102462795[nr] |
| AMEX60DD051177 | TMEM201 |
| AMEX60DD039285 | AMEX60DD039285 |
| AMEX60DDU001008971 | LOC115100255[nr] |
| AMEX60DD021299 | LOC104561287[nr]\|CRHR2[hs] |
| AMEX60DD055969 | CCNT2 |
| AMEX60DD046991 | AMEX60DD046991 |
| AMEX60DD021585 | DPP6 |
| AMEX60DDU001007290 | PLEKHF1 |
| AMEX60DD035904 | MSH2 |

| | |
|---|---|
| AMEX60DD047025 | LOC102094135[nr]\|B3GAT1[hs] |
| AMEX60DD020664 | AMEX60DD020664 |
| AMEX60DDU001042042 | AMEX60DDU001042042 |
| AMEX60DD005061 | AMEX60DD005061 |
| AMEX60DDU001030555 | AMEX60DDU001030555 |
| AMEX60DD053969 | LOC108788716[nr]\|NXPE1[hs] |
| AMEX60DD039128 | ARHGAP28 |
| AMEX60DD046201 | UBOX5 |
| AMEX60DDU001032297 | AMEX60DDU001032297 |
| AMEX60DD043748 | LOC111861057[nr]\|GIN1[hs] |
| AMEX60DDU001017794 | AMEX60DDU001017794 |
| AMEX60DD054552 | LOC115482516[nr]\|MED31[hs] |
| AMEX60DD027728 | AFAP1L1 |
| AMEX60DD000663 | AMEX60DD000663 |
| AMEX60DD056572 | LOC114789697[nr]\|ZNF420[hs] |
| AMEX60DDU001032272 | AMEX60DDU001032272 |
| AMEX60DD017201 | WFDC1 |
| AMEX60DDU001000407 | E1301_TTI023775[nr] |
| AMEX60DDU001017485 | AMEX60DDU001017485 |
| AMEX60DD012221 | SRP54 |
| AMEX60DD048637 | PRRG1 |
| AMEX60DD050882 | MAN1B1[nr] |
| AMEX60DD038006 | LOC115084722[nr] |
| AMEX60DD016905 | PARPI_0005835[nr]\|VANGL2[hs] |
| AMEX60DD047693 | MYO16 |
| AMEX60DD020441 | WDR24 |
| AMEX60DD014265 | UBXN6 |
| AMEX60DD050108 | AMEX60DD050108 |
| AMEX60DD028655 | MYBL2 |
| AMEX60DDU001017014 | AMEX60DDU001017014 |
| AMEX60DD014832 | KHDC4 |
| AMEX60DD015106 | APH1A |
| AMEX60DD005335 | C1QTNF4 |
| AMEX60DDU001019759 | AMEX60DDU001019759 |
| AMEX60DDU001014125 | DHX36.S[nr] |
| AMEX60DDU001008523 | AMEX60DDU001008523 |
| AMEX60DD013672 | AMEX60DD013672 |
| AMEX60DD020380 | LOC115075772[nr]\|ANKFN1[hs] |
| AMEX60DD037251 | PGRMC1 |
| AMEX60DD017336 | GRIN2D[nr] |
| AMEX60DD023979 | IARS1 |
| AMEX60DD005767 | MACO1 |
| AMEX60DD047862 | MAP4K4[hs] |
| AMEX60DD007222 | AMEX60DD007222 |
| AMEX60DD047558 | BLZF1 |

| | |
|---|---|
| AMEX60DD005758 | KDM1A |
| AMEX60DD029941 | PAN2 |
| AMEX60DDU001004148 | AMEX60DDU001004148 |
| AMEX60DD041645 | LOC103543479[nr]\|PIK3C3[hs] |
| AMEX60DD023467 | GRIP2 |
| AMEX60DD005478 | AMEX60DD005478 |
| AMEX60DD007521 | LOC115605349[nr]\|ALG10[hs] |
| AMEX60DD032191 | LOC114595149[nr] |
| AMEX60DD000439 | SNRPD3 |
| AMEX60DD043173 | ZFAND5 |
| AMEX60DDU001041539 | AMEX60DDU001041539 |
| AMEX60DD004018 | TLN2 |
| AMEX60DD040529 | KCNQ3 |
| AMEX60DDU001021012 | AMEX60DDU001021012 |
| AMEX60DD046133 | FABP1[hs] |
| AMEX60DDU001036424 | GGH |
| AMEX60DD006078 | HDAC1.S[nr]\|HDAC1[hs] |
| AMEX60DD013552 | CBARP[nr] |
| AMEX60DD040837 | SCRT1[nr]\|SCRT2[hs] |
| AMEX60DD016232 | LOC112547415[nr] |
| AMEX60DD041973 | C7 |
| AMEX60DD011569 | TRAPPC6B[nr] |
| AMEX60DD045499 | DLC1 |
| AMEX60DD006596 | DR999_PMT09153[nr]\|RMND1[hs] |
| AMEX60DD018782 | PLPPR5 |
| AMEX60DD044237 | MYOZ2 |
| AMEX60DD018139 | NECTIN2 |
| AMEX60DD030496 | XPNPEP3 |
| AMEX60DD046370 | LOC115087992[nr]\|DOCK2[hs] |
| AMEX60DDU001017665 | LOC109063935[nr] |
| AMEX60DD043690 | CREG1 |
| AMEX60DD038914 | RPRD1A |
| AMEX60DDU001001364 | AMEX60DDU001001364 |
| AMEX60DD007775 | WDR3[nr] |
| AMEX60DDU001037283 | AMEX60DDU001037283 |
| AMEX60DD000716 | WSCD2 |
| AMEX60DD015546 | AARS1 |
| AMEX60DD000548 | NCOR2 |
| AMEX60DD056115 | NIFK |
| AMEX60DD037635 | APOOL |
| AMEX60DDU001021513 | AMEX60DDU001021513 |
| AMEX60DD022221 | KRIT1 |
| AMEX60DD046907 | CASR |
| AMEX60DD019196 | AMEX60DD019196 |
| AMEX60DD022219 | CYP51[nr]\|CYP51A1[hs] |

| | |
|---|---|
| AMEX60DD013519 | AXRNBP[nr] |
| AMEX60DD027262 | PRELID3B.S[nr]\|PRELID3B[hs] |
| AMEX60DD010763 | LOC106518253[nr] |
| AMEX60DD018749 | RGS4 |
| AMEX60DD040850 | LOC114789635[nr] |
| AMEX60DDU001022490 | AMEX60DDU001022490 |
| AMEX60DD019799 | LOC115791283[nr] |
| AMEX60DD031861 | S1PR2 |
| AMEX60DDU001036235 | AMEX60DDU001036235 |
| AMEX60DD016848 | AMEX60DD016848 |
| AMEX60DDU001024534 | AMEX60DDU001024534 |
| AMEX60DD054310 | VKORC1L1 |
| AMEX60DD017029 | UTP4 |
| AMEX60DD016303 | XICL[nr]\|CDKN1B[hs] |
| AMEX60DD041156 | AMEX60DD041156 |
| AMEX60DD004237 | GLCE |
| AMEX60DD036435 | XPO5 |
| AMEX60DD054831 | LOC108785582[nr]\|LOC340211[hs] |
| AMEX60DD051145 | TARDBP.S[nr]\|TARDBP[hs] |
| AMEX60DD054747 | SHPK |
| AMEX60DDU001014209 | AMEX60DDU001014209 |
| AMEX60DD006638 | AMEX60DD006638 |
| AMEX60DDU001004023 | AMEX60DDU001004023 |
| AMEX60DD037737 | LOC115363076[nr]\|HARBI1[hs] |
| AMEX60DDU001037173 | AMEX60DDU001037173 |
| AMEX60DDU001017926 | LOC109111278[nr] |
| AMEX60DD005375 | SMPDL3B |
| AMEX60DD007401 | AMEX60DD007401 |
| AMEX60DD012123 | RYR3 |
| AMEX60DDU001041759 | AMEX60DDU001041759 |
| AMEX60DD023820 | ARPC3 |
| AMEX60DDU001018054 | AMEX60DDU001018054 |
| AMEX60DDU001010967 | AMEX60DDU001010967 |
| AMEX60DD000625 | WDR66 |
| AMEX60DD035934 | PRKCE |
| AMEX60DDU001030830 | AMEX60DDU001030830 |
| AMEX60DD049631 | TMEM135 |
| AMEX60DD002048 | MONAX_5E042857[nr]\|PCOLCE2[hs] |
| AMEX60DDU001035161 | AMEX60DDU001035161 |
| AMEX60DD012903 | TP53[hs] |
| AMEX60DD000552 | RFLNA.L[nr]\|RFLNA[hs] |
| AMEX60DD052832 | AMEX60DD052832 |
| AMEX60DDU001042171 | LOC110073471[nr] |
| AMEX60DDU001004133 | AMEX60DDU001004133 |
| AMEX60DD002405 | AMEX60DD002405 |

| | |
|---|---|
| AMEX60DD024922 | AMEX60DD024922 |
| AMEX60DD010628 | GPANK1 |
| AMEX60DD033518 | KHDRBS2 |
| AMEX60DD009249 | LAMTOR5[nr] |
| AMEX60DD014271 | SH3GL1 |
| AMEX60DDU001041633 | AMEX60DDU001041633 |
| AMEX60DD030860 | LOC115473360[nr] |
| AMEX60DDU001035103 | AMEX60DDU001035103 |
| AMEX60DD034167 | GOPC |
| AMEX60DD023211 | LOC115091159[nr] |
| AMEX60DD038284 | E1301_TTI003913[nr] |
| AMEX60DDU001003438 | AMEX60DDU001003438 |
| AMEX60DDU001001980 | AMEX60DDU001001980 |
| AMEX60DD030370 | LOC104544581[nr]\|DOCK2[hs] |
| AMEX60DD010836 | BRD2 |
| AMEX60DD014953 | CCH79_00010818[nr] |
| AMEX60DDU001006988 | AMEX60DDU001006988 |
| AMEX60DD038222 | MTCL1 |
| AMEX60DDU001009772 | AMEX60DDU001009772 |
| AMEX60DD038492 | DR999_PMT12421[nr]\|RNF144B[hs] |
| AMEX60DD011103 | TRAF3[nr] |
| AMEX60DDU001030137 | ROHU_000406[nr] |
| AMEX60DD024628 | YIF1B.S[nr]\|YIF1B[hs] |
| AMEX60DD006710 | GOLT1B[nr] |
| AMEX60DD045376 | AMEX60DD045376 |
| AMEX60DD029715 | ZBTB39 |
| AMEX60DD018851 | TRMT13 |
| AMEX60DD054065 | NUP88 |
| AMEX60DD023797 | SYN[nr]\|SYNPR[hs] |
| AMEX60DD052237 | AMEX60DD052237 |
| AMEX60DDU001000483 | AMEX60DDU001000483 |
| AMEX60DD025522 | TSR2 |
| AMEX60DDU001004950 | AMEX60DDU001004950 |
| AMEX60DDU001041521 | LOC102452183[nr] |
| AMEX60DD008529 | LOC102346343[nr]\|MGAT4C[hs] |
| AMEX60DDU001002949 | LOC114668437[nr] |
| AMEX60DD034408 | ACAT2.L[nr]\|ACAT2[hs] |
| AMEX60DDU001010062 | AMEX60DDU001010062 |
| AMEX60DDU001013777 | AMEX60DDU001013777 |
| AMEX60DD031392 | LOC104496691[nr]\|TBC1D16[hs] |
| AMEX60DD002298 | TF-A[nr] |
| AMEX60DD051505 | AMEX60DD051505 |
| AMEX60DD050586 | SLC2A8 |
| AMEX60DDU001009000 | LOC111570753[nr] |
| AMEX60DDU001038860 | SLC16A6 |

| | |
|---|---|
| AMEX60DD047561 | AMEX60DD047561 |
| AMEX60DD056219 | LOC100555387[nr]\|IGFBP5[hs] |
| AMEX60DDU001025700 | AMEX60DDU001025700 |
| AMEX60DD011874 | EI555_001674[nr]\|DAAM1[hs] |
| AMEX60DDU001032608 | AMEX60DDU001032608 |
| AMEX60DD030318 | AMEX60DD030318 |
| AMEX60DD048219 | GSONMT00027580001[nr]\|UNKNOWN[hs] |
| AMEX60DD009885 | FAM171A2 |
| AMEX60DD022420 | NEBL |
| AMEX60DDU001002404 | RAB3A |
| AMEX60DDU001020338 | AMEX60DDU001020338 |
| AMEX60DD002588 | TACC1 |
| AMEX60DD033258 | LOC113746826[nr] |
| AMEX60DDU001016824 | LOC114595149[nr] |
| AMEX60DD041212 | LOC108803380[nr]\|PRDM9[hs] |
| AMEX60DD044641 | AMEX60DD044641 |
| AMEX60DD045984 | GRK4 |
| AMEX60DDU001005210 | AMEX60DDU001005210 |
| AMEX60DD006167 | TRIT1 |
| AMEX60DD011151 | C-FOS[nr]\|FOS[hs] |
| AMEX60DD005642 | RPS6KA1 |
| AMEX60DD044052 | GRID2 |
| AMEX60DD012285 | TSP-1[nr]\|THBS1[hs] |
| AMEX60DD016342 | FTH1[hs] |
| AMEX60DDU001034439 | AMEX60DDU001034439 |
| AMEX60DDU001042072 | Y1Q_0016857[nr] |
| AMEX60DD031082 | ZNF207.S[nr]\|ZNF207[hs] |
| AMEX60DD004450 | LOC104625452[nr]\|MUC5AC[hs] |
| AMEX60DDU001035232 | NYNRIN[hs] |
| AMEX60DD015013 | PARPI_0023435[nr]\|ILF2[hs] |
| AMEX60DDU001019523 | D9C73_028176[nr] |
| AMEX60DD009005 | EIF2D |
| AMEX60DD015525 | LOC102352541[nr] |
| AMEX60DD020844 | NTHL1[hs] |
| AMEX60DD055389 | LANCL1 |
| AMEX60DD012154 | AKAP6 |
| AMEX60DDU001030380 | AMEX60DDU001030380 |
| AMEX60DDU001003611 | AMEX60DDU001003611 |
| AMEX60DD025283 | TRPT1 |
| AMEX60DD023888 | AMEX60DD023888 |
| AMEX60DD023503 | MBD4.L[nr] |
| AMEX60DD032008 | DOCK6[nr]\|DOCK7[hs] |
| AMEX60DD010856 | HLA-A[hs] |
| AMEX60DD028731 | BNIP1 |
| AMEX60DD054591 | CCDC92B |

| | |
|---|---|
| AMEX60DD013146 | GAL3ST4[nr]\|GAL3ST2[hs] |
| AMEX60DD021941 | SKAP2 |
| AMEX60DD012670 | PSMB6.L[nr] |
| AMEX60DD056619 | AMEX60DD056619 |
| AMEX60DDU001001226 | LOC113651754[nr] |
| AMEX60DD047005 | AMEX60DD047005 |
| AMEX60DD010977 | PPP1R10 |
| AMEX60DD037819 | LOC115094362[nr]\|GABRB3[hs] |
| AMEX60DDU001000400 | AMEX60DDU001000400 |
| AMEX60DD002121 | LOC115098937[nr]\|SP100[hs] |
| AMEX60DD037070 | AMEX60DD037070 |
| AMEX60DD029114 | FAM234B |
| AMEX60DD012866 | LOC100049440[nr]\|HES1[hs] |
| AMEX60DDU001012939 | AMEX60DDU001012939 |
| AMEX60DD003637 | MPHOSPH10 |
| AMEX60DD030615 | TBCD |
| AMEX60DD029481 | HNRNPA1[nr] |
| AMEX60DD054433 | MDH2 |
| AMEX60DDU001004946 | AMEX60DDU001004946 |
| AMEX60DD046930 | STXBP5L |
| AMEX60DD000653 | P2RX7 |
| AMEX60DD010250 | AMEX60DD010250 |
| AMEX60DDU001005145 | HSPA13 |
| AMEX60DD024121 | HEMK1 |
| AMEX60DD025826 | RSL1D1 |
| AMEX60DD021289 | AMEX60DD021289 |
| AMEX60DD022582 | LOC113405166[nr]\|TMEM108[hs] |
| AMEX60DD017011 | NQO1[nr] |
| AMEX60DDU001010633 | OSTM1[nr] |
| AMEX60DDU001006137 | AMEX60DDU001006137 |
| AMEX60DD010433 | LOC115082302[nr] |
| AMEX60DDU001020842 | AMEX60DDU001020842 |
| AMEX60DD042671 | PAM |
| AMEX60DD035409 | AMEX60DD035409 |
| AMEX60DD054162 | SPNS2 |
| AMEX60DDU001031557 | LOC115403625[nr]\|ERVI-1[hs] |
| AMEX60DD019143 | AMEX60DD019143 |
| AMEX60DDU001033112 | LOC102444972[nr] |
| AMEX60DDU001040471 | AMEX60DDU001040471 |
| AMEX60DDU001010022 | AMEX60DDU001010022 |
| AMEX60DD006813 | CDKN1B |
| AMEX60DD044228 | USP53 |
| AMEX60DD042402 | ENC1 |
| AMEX60DD006778 | KRAS[nr] |
| AMEX60DDU001024007 | AMEX60DDU001024007 |

| | |
|---|---|
| AMEX60DD028867 | LOC114022598[nr]\|LOC105373926[hs] |
| AMEX60DD040930 | LOC114199491[nr]\|ZNF268[hs] |
| AMEX60DD056514 | AMEX60DD056514 |
| AMEX60DDU001001465 | AMEX60DDU001001465 |
| AMEX60DD040942 | PRDM9 |
| AMEX60DD006514 | LOC115125240[nr] |
| AMEX60DD025338 | AB205_0017970[nr] |
| AMEX60DD049538 | FAM76B |
| AMEX60DD052486 | PHYHIPL |
| AMEX60DD051372 | TPRG1L |
| AMEX60DD000518 | WDR3[nr]\|UNKNOWN[hs] |
| AMEX60DD051068 | MEGF9 |
| AMEX60DD039112 | AMEX60DD039112 |
| AMEX60DD030199 | PCDH1 |
| AMEX60DD046621 | ZNF432[nr] |
| AMEX60DD045164 | PSMC6.L[nr] |
| AMEX60DD019981 | MMACHC[nr] |
| AMEX60DDU001007751 | TOE1 |
| AMEX60DD000829 | AMEX60DD000829 |
| AMEX60DD054066 | RABEP1 |
| AMEX60DD044154 | HSDL2 |
| AMEX60DD030564 | TMEM220 |
| AMEX60DD055379 | AMEX60DD055379 |
| AMEX60DD042336 | SDHAF1[nr] |
| AMEX60DD022680 | AMEX60DD022680 |
| AMEX60DD027293 | LOC111946802[nr]\|RAB22A[hs] |
| AMEX60DD047181 | AMEX60DD047181 |
| AMEX60DDU001028469 | PDE4DIP[hs] |
| AMEX60DD015732 | LOC107585294[nr] |
| AMEX60DD028911 | FSTL4 |
| AMEX60DD053421 | N/A |
| AMEX60DDU001034642 | AMEX60DDU001034642 |
| AMEX60DD030787 | MXRA7 |
| AMEX60DDU001010623 | AMEX60DDU001010623 |
| AMEX60DD025166 | TM7SF2 |
| AMEX60DDU001041227 | AMEX60DDU001041227 |
| AMEX60DD006373 | PPHLN1 |
| AMEX60DD024626 | KCNK6 |
| AMEX60DD029912 | RNF41 |
| AMEX60DD007279 | LOC102698631[nr]\|CRYBB1[hs] |
| AMEX60DDU001040506 | AMEX60DDU001040506 |
| AMEX60DD040114 | PDP1 |
| AMEX60DDU001021293 | AMEX60DDU001021293 |
| AMEX60DD011201 | AHSA1 |
| AMEX60DD040735 | EXOSC4[nr] |

| | |
| --- | --- |
| AMEX60DD035620 | RPS16 |
| AMEX60DD016758 | AMEX60DD016758 |
| AMEX60DD052642 | CPEB3 |
| AMEX60DDU001015017 | AMEX60DDU001015017 |
| AMEX60DD039620 | RNF125 |
| AMEX60DD044787 | AMEX60DD044787 |
| AMEX60DD016759 | GAN |
| AMEX60DD007333 | ERCC1 |
| AMEX60DDU001008192 | DOT1L |
| AMEX60DD056401 | AMEX60DD056401 |
| AMEX60DD039467 | THOC1 |
| AMEX60DD043057 | PTCH1 |
| AMEX60DD012146 | MEIS2 |
| AMEX60DD055194 | INPP1 |
| AMEX60DDU001003122 | LOC102929463[nr]\|RASL11A[hs] |
| AMEX60DD024678 | AMEX60DD024678 |
| AMEX60DD046188 | SMOX |
| AMEX60DD015724 | RRNAD1 |
| AMEX60DDU001014404 | LOC108698892[nr] |
| AMEX60DD011128 | EXOC5 |
| AMEX60DD044246 | MANBA |
| AMEX60DD006059 | TXLNA |
| AMEX60DD031340 | BAIAP2 |
| AMEX60DDU001017989 | AMEX60DDU001017989 |
| AMEX60DD031395 | CBX8[nr] |
| AMEX60DDU001014809 | AMEX60DDU001014809 |
| AMEX60DD051060 | RGS3 |
| AMEX60DDU001041524 | AMEX60DDU001041524 |
| AMEX60DDU001036415 | AMEX60DDU001036415 |
| AMEX60DDU001041890 | AMEX60DDU001041890 |
| AMEX60DD003374 | PPIP5K1 |
| AMEX60DD047000 | AMEX60DD047000 |
| AMEX60DDU001041624 | AMEX60DDU001041624 |
| AMEX60DD017283 | LOC103307297[nr] |
| AMEX60DD015449 | ELMO3 |
| AMEX60DD010969 | AMEX60DD010969 |
| AMEX60DD015569 | CENPT |
| AMEX60DD013961 | AMEX60DD013961 |
| AMEX60DD010902 | AMEX60DD010902 |
| AMEX60DD045413 | SORBS2 |
| AMEX60DDU001014048 | AMEX60DDU001014048 |
| AMEX60DD048141 | LOC101872673[nr]\|ATP11A[hs] |
| AMEX60DD033350 | MYT1L |
| AMEX60DD001044 | AMEX60DD001044 |
| AMEX60DD041902 | DR999_PMT05120[nr]\|IL7R[hs] |

| | |
|---|---|
| AMEX60DD004766 | DR999_PMT17814[nr]\|TMEM9B[hs] |
| AMEX60DD009824 | NBR1 |
| AMEX60DD044699 | PARPI_0000846[nr]\|CAMK2D[hs] |
| AMEX60DD011360 | LOC108930816[nr]\|HSP90AA1[hs] |
| AMEX60DD020680 | LOC115076233[nr]\|COX19[hs] |
| AMEX60DD037818 | NUP62CL[nr]\|DKFZP547L134[hs] |
| AMEX60DDU001007264 | AMEX60DDU001007264 |
| AMEX60DD035657 | CCT4[nr] |
| AMEX60DD006495 | TTC38 |
| AMEX60DD003289 | NGRN |
| AMEX60DD009770 | PSMD11 |
| AMEX60DDU001028423 | LOC113648302[nr] |
| AMEX60DD010742 | DXO |
| AMEX60DDU001028937 | AMEX60DDU001028937 |
| AMEX60DD051304 | LOC108797109[nr]\|CDK11B[hs] |
| AMEX60DD024345 | Z043_100673[nr]\|GMFG[hs] |
| AMEX60DD027352 | CSTF1 |
| AMEX60DD028132 | LOC112544609[nr] |
| AMEX60DD011451 | FCF1[hs] |
| AMEX60DDU001040107 | AMEX60DDU001040107 |
| AMEX60DDU001004642 | AMEX60DDU001004642 |
| AMEX60DDU001036284 | AMEX60DDU001036284 |
| AMEX60DDU001009338 | AMEX60DDU001009338 |
| AMEX60DD033101 | SDC1.L[nr]\|SDC1[hs] |
| AMEX60DD010431 | LOC115468282[nr]\|TRIM39[hs] |
| AMEX60DDU001033383 | AMEX60DDU001033383 |
| AMEX60DD042079 | ARL15 |
| AMEX60DD040554 | ST3GAL1 |
| AMEX60DDU001005606 | AMEX60DDU001005606 |
| AMEX60DD051494 | CELAPHUS_00014730[nr]\|KIF17[hs] |
| AMEX60DD020876 | AMEX60DD020876 |
| AMEX60DD051325 | PRKCZ |
| AMEX60DDU001029334 | LOC114842160[nr]\|ERV3-2[hs] |
| AMEX60DD048021 | ST6GAL2 |
| AMEX60DD005777 | RUNX3 |
| AMEX60DD046364 | AMEX60DD046364 |
| AMEX60DD040749 | VPS28.L[nr]\|VPS28[hs] |
| AMEX60DDU001002594 | TGFBI |
| AMEX60DDU001020583 | AMEX60DDU001020583 |
| AMEX60DDU001038353 | AMEX60DDU001038353 |
| AMEX60DD015819 | LOC115080455[nr]\|ZNF25[hs] |
| AMEX60DD050489 | RALGPS1 |
| AMEX60DD036166 | TAF1A |
| AMEX60DD023897 | FAM19A1[nr]\|TAFA1[hs] |
| AMEX60DDU001027056 | AMEX60DDU001027056 |

| | |
| --- | --- |
| AMEX60DDU001010107 | AMEX60DDU001010107 |
| AMEX60DD005491 | AMEX60DD005491 |
| AMEX60DD038738 | MED10 |
| AMEX60DD024825 | DMWD[nr]\|WDR20[hs] |
| AMEX60DD031181 | SLC16A6.L[nr]\|SLC16A6[hs] |
| AMEX60DD024639 | PPP1R14A |
| AMEX60DD055787 | AMEX60DD055787 |
| AMEX60DD050359 | EYF80_031112[nr] |
| AMEX60DD054615 | AMEX60DD054615 |
| AMEX60DD014975 | S100A10 |
| AMEX60DD023510 | LOC113745985[nr] |
| AMEX60DD046324 | LOC102374516[nr]\|TRIM39[hs] |
| AMEX60DD051751 | ANXA7 |
| AMEX60DD006936 | BCL2L13 |
| AMEX60DD016396 | LOC115080303[nr]\|GAL[hs] |
| AMEX60DD042000 | HMGCS1 |
| AMEX60DDU001018754 | AMEX60DDU001018754 |
| AMEX60DD028352 | PRRT2 |
| AMEX60DD012220 | LOC114816551[nr] |
| AMEX60DDU001002159 | AMEX60DDU001002159 |
| AMEX60DD026883 | TAPBPL |
| AMEX60DD025709 | FBXL18 |
| AMEX60DD039899 | LOC104493542[nr]\|KCNB2[hs] |
| AMEX60DD004974 | AMEX60DD004974 |
| AMEX60DD015452 | EXOC3L1[nr]\|EXOC3[hs] |
| AMEX60DD053512 | AMEX60DD053512 |
| AMEX60DD046612 | LOC112868195[nr]\|ZNF850[hs] |
| AMEX60DD048175 | GGACT |
| AMEX60DDU001014847 | AMEX60DDU001014847 |
| AMEX60DD023690 | SUSD3 |
| AMEX60DD043677 | AMEX60DD043677 |
| AMEX60DDU001008614 | AMEX60DDU001008614 |
| AMEX60DDU001031177 | AMEX60DDU001031177 |
| AMEX60DDU001021973 | AMEX60DDU001021973 |
| AMEX60DD007377 | FTSJ3 |
| AMEX60DD055187 | OSGEPL1 |
| AMEX60DD006415 | MED21 |
| AMEX60DD028638 | DLGAP4 |
| AMEX60DDU001021940 | XELAEV_18000510MG[nr] |
| AMEX60DD004183 | AMEX60DD004183 |
| AMEX60DDU001007828 | AMEX60DDU001007828 |
| AMEX60DDU001032881 | AMEX60DDU001032881 |
| AMEX60DDU001031688 | AMEX60DDU001031688 |
| AMEX60DDU001004849 | AMEX60DDU001004849 |
| AMEX60DD037553 | HTR2C |

| | |
|---|---|
| AMEX60DDU001041549 | LOC102462795[nr] |
| AMEX60DD051219 | AGRN |
| AMEX60DD051618 | PSD[hs] |
| AMEX60DD015100 | AMEX60DD015100 |
| AMEX60DD026039 | LOC115083997[nr]\|NACAD[hs] |
| AMEX60DD051099 | NPPA.S[nr] |
| AMEX60DDU001028891 | AMEX60DDU001028891 |
| AMEX60DD011897 | LOC100221884[nr]\|DESI2[hs] |
| AMEX60DDU001028014 | AMEX60DDU001028014 |
| AMEX60DD002586 | FGFR1 |
| AMEX60DD047405 | ADAMTS1[nr] |
| AMEX60DDU001028938 | AMEX60DDU001028938 |
| AMEX60DD001307 | CAMK2B |
| AMEX60DD038741 | AMEX60DD038741 |
| AMEX60DD001889 | P2RY1 |
| AMEX60DDU001000716 | TLR3[hs] |
| AMEX60DD035244 | LGALS8 |
| AMEX60DD011076 | TMEM179 |
| AMEX60DD010319 | ZPBP2 |
| AMEX60DDU001035547 | LOC108712374[nr] |
| AMEX60DD045387 | CENPU |
| AMEX60DD037750 | AMEX60DD037750 |
| AMEX60DDU001019577 | LOC113837993[nr] |
| AMEX60DD026041 | CCM2 |
| AMEX60DDU001035871 | AMEX60DDU001035871 |
| AMEX60DD022328 | AMEX60DD022328 |
| AMEX60DD054947 | AMEX60DD054947 |
| AMEX60DD013941 | AMEX60DD013941 |
| AMEX60DD014198 | AMEX60DD014198 |
| AMEX60DD015632 | AMEX60DD015632 |
| AMEX60DD018408 | AMEX60DD018408 |
| AMEX60DD054081 | OMG |
| AMEX60DD056520 | AMEX60DD056520 |
| AMEX60DDU001033476 | SH2B2[nr] |
| AMEX60DD042762 | MCC |
| AMEX60DD035606 | SPRED2 |
| AMEX60DD048329 | CPOX |
| AMEX60DDU001027887 | AMEX60DDU001027887 |
| AMEX60DD046380 | NAT8.1[nr] |
| AMEX60DDU001015290 | GSONMT00032911001[nr] |
| AMEX60DD006025 | AMEX60DD006025 |
| AMEX60DD012847 | AMEX60DD012847 |
| AMEX60DD033597 | KCNQ5 |
| AMEX60DDU001016189 | AMEX60DDU001016189 |
| AMEX60DD014277 | FSD1 |

| | |
|---|---|
| AMEX60DD000550 | AMEX60DD000550 |
| AMEX60DD025193 | DPF2 |
| AMEX60DD035993 | KCNG3 |
| AMEX60DDU001006122 | AMEX60DDU001006122 |
| AMEX60DD046466 | LOC100670026[nr]\|ZNF350[hs] |
| AMEX60DDU001038928 | AMEX60DDU001038928 |
| AMEX60DD032779 | ELP3 |
| AMEX60DD006533 | TMEM19 |
| AMEX60DD007063 | LOC115470720[nr] |
| AMEX60DD045035 | DCLK2 |
| AMEX60DD052234 | AMEX60DD052234 |
| AMEX60DD021627 | RNF32 |
| AMEX60DD000535 | CIT[hs] |
| AMEX60DD028863 | PCMT1 |
| AMEX60DD030520 | MGP |
| AMEX60DD023732 | ERC2 |
| AMEX60DD029183 | PMM1 |
| AMEX60DD034286 | RDH13 |
| AMEX60DD012846 | AGFG2 |
| AMEX60DD010134 | LOC110368244[nr] |
| AMEX60DD010838 | LOC115080508[nr]\|HLA-DMA[hs] |
| AMEX60DD046465 | AMEX60DD046465 |
| AMEX60DD043727 | CNOT6L |
| AMEX60DD055802 | WDSUB1 |
| AMEX60DDU001020389 | LOC102461666[nr] |
| AMEX60DD029924 | ZC3H10 |
| AMEX60DDU001037384 | AMEX60DDU001037384 |
| AMEX60DDU001035071 | AMEX60DDU001035071 |
| AMEX60DDU001010211 | LOC111559200[nr] |
| AMEX60DDU001041449 | LOC115084588[nr] |
| AMEX60DD028597 | RAB5IF |
| AMEX60DDU001016616 | AMEX60DDU001016616 |
| AMEX60DD034150 | MAN1A1[nr]\|MAN1C1[hs] |
| AMEX60DD045843 | BOD1L1 |
| AMEX60DD002837 | ATP6V1B2 |
| AMEX60DD029594 | SPRYD3 |
| AMEX60DD052883 | AMEX60DD052883 |
| AMEX60DDU001028769 | LOC112842973[nr] |
| AMEX60DD042179 | RAB3C |
| AMEX60DDU001040959 | AMEX60DDU001040959 |
| AMEX60DDU001017758 | AMEX60DDU001017758 |
| AMEX60DD043901 | AMEX60DD043901 |
| AMEX60DD017661 | AMEX60DD017661 |
| AMEX60DDU001011972 | LOC102461666[nr] |
| AMEX60DD004502 | MOB2 |

| | |
|---|---|
| AMEX60DD019163 | CELAPHUS_00002311[nr] |
| AMEX60DD045752 | CIB84_011144[nr]\|PI4K2B[hs] |
| AMEX60DD027927 | KDM3B[nr] |
| AMEX60DD004492 | AMEX60DD004492 |
| AMEX60DD041987 | AMEX60DD041987 |
| AMEX60DD012041 | GPHN[hs] |
| AMEX60DDU001029910 | AMEX60DDU001029910 |
| AMEX60DD038203 | APCDD1 |
| AMEX60DD047991 | GHR[hs] |
| AMEX60DD000739 | CORO1C[nr] |
| AMEX60DD010877 | AMEX60DD010877 |
| AMEX60DD035666 | ACYP2 |
| AMEX60DD053340 | CUZD1 |
| AMEX60DD019742 | LOC115100087[nr]\|CYP4B1[hs] |
| AMEX60DD009779 | WNK4 |
| AMEX60DDU001005678 | AMEX60DDU001005678 |
| AMEX60DD010440 | LOC115085685[nr]\|TRIM39[hs] |
| AMEX60DD011514 | BAHD1 |
| AMEX60DD011565 | CHAC1 |
| AMEX60DD049010 | SETDB2 |
| AMEX60DDU001006325 | AMEX60DDU001006325 |
| AMEX60DD038197 | NAPG |
| AMEX60DD030115 | ANXA6 |
| AMEX60DD037334 | LOC115474716[nr]\|EOLA1[hs] |
| AMEX60DDU001028896 | AMEX60DDU001028896 |
| AMEX60DD028828 | AMEX60DD028828 |
| AMEX60DD018460 | SEC22B |
| AMEX60DDU001008326 | AMEX60DDU001008326 |
| AMEX60DD007239 | VPS37C |
| AMEX60DD053720 | BCO2 |
| AMEX60DD003673 | UNC13C |
| AMEX60DD018307 | ABCD3 |
| AMEX60DDU001010672 | AMEX60DDU001010672 |
| AMEX60DD013982 | SUGP2 |
| AMEX60DD003379 | LOC115082226[nr]\|TUBGCP4[hs] |
| AMEX60DDU001021972 | AMEX60DDU001021972 |
| AMEX60DD041093 | LOC114508043[nr]\|GIMAP7[hs] |
| AMEX60DD029381 | AMEX60DD029381 |
| AMEX60DDU001021641 | LOC112547415[nr] |
| AMEX60DD034201 | AMEX60DD034201 |
| AMEX60DD002918 | ADD2 |
| AMEX60DD041799 | TXNL1 |
| AMEX60DD050552 | PSMB7.S[nr]\|PSMB7[hs] |
| AMEX60DD027627 | HNF4A |
| AMEX60DD027152 | SCRT2 |

| | |
|---|---|
| AMEX60DD001508 | ALG3 |
| AMEX60DDU001025057 | DXO[nr] |
| AMEX60DDU001016477 | AMEX60DDU001016477 |
| AMEX60DD011320 | CYP46A1.3.L[nr]\|CYP46A1[hs] |
| AMEX60DDU001017698 | LOC108794750[nr]\|LOC100130764[hs] |
| AMEX60DD010631 | XB22063241[PROVISIONAL:LY6A2][nr] |
| AMEX60DDU001029969 | TMEM196 |
| AMEX60DDU001009863 | LOC113659976[nr] |
| AMEX60DDU001026108 | SPATA32[nr] |
| AMEX60DDU001032122 | LOC114789635[nr]\|ZNF665[hs] |
| AMEX60DD010192 | SKAP1 |
| AMEX60DD025415 | LOC102691899[nr] |
| AMEX60DD052886 | KCNIP2 |
| AMEX60DD045602 | LOC104951079[nr]\|GABRA2[hs] |
| AMEX60DD035917 | AMEX60DD035917 |
| AMEX60DDU001042001 | ROHU_007131[nr]\|LOC105373926[hs] |
| AMEX60DD002447 | PARPI_0000285[nr]\|VAMP2[hs] |
| AMEX60DD041859 | TARS1 |
| AMEX60DD023693 | CARD19[nr] |
| AMEX60DDU001015039 | AMEX60DDU001015039 |
| AMEX60DDU001005116 | SAMSN1[nr] |
| AMEX60DDU001030612 | AMEX60DDU001030612 |
| AMEX60DD024388 | CAPNS1 |
| AMEX60DD047300 | LOC108701822[nr] |
| AMEX60DDU001020098 | AMEX60DDU001020098 |
| AMEX60DD028666 | DR999_PMT11310[nr]\|PTPRT[hs] |
| AMEX60DD019165 | FNBP1L |
| AMEX60DDU001011948 | AMEX60DDU001011948 |
| AMEX60DD024964 | LECT2 |
| AMEX60DD022890 | LOC101942877[nr]\|TRIM39[hs] |
| AMEX60DDU001017660 | AMEX60DDU001017660 |
| AMEX60DDU001030361 | AMEX60DDU001030361 |
| AMEX60DDU001019209 | LOC115384260[nr] |
| AMEX60DD031327 | SLC38A10 |
| AMEX60DD018028 | AMEX60DD018028 |
| AMEX60DD025733 | FSCN1 |
| AMEX60DD042415 | UTP15 |
| AMEX60DD026711 | AMEX60DD026711 |
| AMEX60DDU001026693 | AMEX60DDU001026693 |
| AMEX60DD024272 | HNRNPL[hs] |
| AMEX60DD025096 | LOC115098279[nr] |
| AMEX60DD009672 | PSMC5 |
| AMEX60DD009751 | LOC114595149[nr] |
| AMEX60DD048665 | IPO5 |
| AMEX60DD041756 | ME2 |

| | |
|---|---|
| AMEX60DDU001023384 | LOC112547415[nr] |
| AMEX60DD025868 | TECPR1 |
| AMEX60DDU001011114 | AMEX60DDU001011114 |
| AMEX60DD032741 | EFR3B |
| AMEX60DD006205 | AMEX60DD006205 |
| AMEX60DD014272 | MPND |
| AMEX60DD011372 | LOC115089665[nr]\|ITPK1[hs] |
| AMEX60DD004146 | WDR93 |
| AMEX60DD055015 | RAPH1 |
| AMEX60DD016693 | URI1 |
| AMEX60DD022195 | STEAP4 |
| AMEX60DD004736 | MONAX_5E018898[nr] |
| AMEX60DD035029 | FYN |
| AMEX60DD028347 | TAOK2 |
| AMEX60DD052735 | PTPRE |
| AMEX60DDU001007100 | CACNB3 |
| AMEX60DDU001013048 | ZNF180[nr]\|ZNF182[hs] |
| AMEX60DD023495 | TMCC1 |
| AMEX60DD036042 | RCOR3[nr] |
| AMEX60DD053536 | DR999_PMT10939[nr]\|NTM[hs] |
| AMEX60DD053891 | SPAG6.S[nr]\|SPAG6[hs] |
| AMEX60DD029085 | LOC115084931[nr]\|LUC7L2[hs] |
| AMEX60DDU001022195 | AMEX60DDU001022195 |
| AMEX60DD013475 | THOP1 |
| AMEX60DD046803 | LOC113406410[nr]\|WDR4[hs] |
| AMEX60DD049371 | PSPC1 |
| AMEX60DDU001022320 | LOC112843289[nr] |
| AMEX60DD047692 | LOC115092485[nr]\|MYO16[hs] |
| AMEX60DDU001002453 | TAFII70[nr]\|TAF6[hs] |
| AMEX60DDU001020908 | PARPI_0013120[nr] |
| AMEX60DD010326 | PSMD3 |
| AMEX60DDU001039793 | AMEX60DDU001039793 |
| AMEX60DD040809 | NUGGC[nr] |
| AMEX60DD054698 | DOC2B.S[nr]\|DOC2B[hs] |
| AMEX60DDU001031538 | AMEX60DDU001031538 |
| AMEX60DD029940 | DGKA |
| AMEX60DDU001004313 | Y1Q_0015659[nr] |
| AMEX60DD053692 | DRD2 |
| AMEX60DDU001020703 | AMEX60DDU001020703 |
| AMEX60DD027037 | MONAX_5E039473[nr]\|ERLEC1[hs] |
| AMEX60DD052019 | NRG3 |
| AMEX60DD044338 | FOCAD |
| AMEX60DDU001007148 | RTL1[hs] |
| AMEX60DDU001033700 | AMEX60DDU001033700 |
| AMEX60DD046609 | AMEX60DD046609 |

| | |
|---|---|
| AMEX60DD024169 | TUSC2 |
| AMEX60DD043800 | AMEX60DD043800 |
| AMEX60DDU001028855 | NEMP2 |
| AMEX60DDU001003845 | AMEX60DDU001003845 |
| AMEX60DD053436 | LOC107106186[nr] |
| AMEX60DD040889 | LOC103281413[nr]\|ZNF268[hs] |
| AMEX60DD031482 | ALYREF |
| AMEX60DD024064 | WDR82 |
| AMEX60DD042910 | AMEX60DD042910 |
| AMEX60DD052099 | KAZN |
| AMEX60DDU001021873 | AMEX60DDU001021873 |
| AMEX60DDU001011969 | AMEX60DDU001011969 |
| AMEX60DDU001000730 | LOC115561610[nr] |
| AMEX60DD042352 | F2R |
| AMEX60DD013668 | AMEX60DD013668 |
| AMEX60DD026683 | EYF80_026140[nr] |
| AMEX60DD038340 | EOD39_8412[nr]\|ECHS1[hs] |
| AMEX60DD028460 | PARPI_0001173[nr]\|EIF2S2[hs] |
| AMEX60DDU001022556 | AMEX60DDU001022556 |
| AMEX60DD040254 | SLC25A32 |
| AMEX60DD049951 | LOC112546789[nr]\|KIAA1702[hs] |
| AMEX60DD036008 | PKDCC |
| AMEX60DDU001005383 | LOC104942223[nr] |
| AMEX60DDU001017406 | LOC106098505[nr] |
| AMEX60DD028578 | AHCY[nr] |
| AMEX60DD054201 | RPL29 |
| AMEX60DD035565 | AMEX60DD035565 |
| AMEX60DDU001037065 | AMEX60DDU001037065 |
| AMEX60DDU001009737 | ZNF300[nr]\|ZNF268[hs] |
| AMEX60DD055790 | RBMS1 |
| AMEX60DD021038 | AMEX60DD021038 |
| AMEX60DDU001008952 | CNPPD1 |
| AMEX60DDU001034605 | AMEX60DDU001034605 |
| AMEX60DD031895 | ICAM5[nr] |
| AMEX60DD003517 | ADAMTS17 |
| AMEX60DD015683 | ARHGEF11 |
| AMEX60DD015783 | N/A |
| AMEX60DD031356 | AMEX60DD031356 |
| AMEX60DD045907 | DV515_00002949[nr]\|JAKMIP1[hs] |
| AMEX60DD042633 | AMEX60DD042633 |
| AMEX60DDU001004295 | AMEX60DDU001004295 |
| AMEX60DDU001025903 | TENM1 |
| AMEX60DD051241 | C1QTNF12 |
| AMEX60DD044502 | LEF1 |
| AMEX60DD044779 | LOC115459062[nr] |

| | |
|---|---|
| AMEX60DDU001002721 | ZBP1[nr] |
| AMEX60DD038300 | F13A1[hs] |
| AMEX60DD008979 | LOC115482058[nr]\|CD55[hs] |
| AMEX60DD047979 | CDKL5 |
| AMEX60DD022593 | ACP3 |
| AMEX60DDU001028121 | LOC115388170[nr] |
| AMEX60DD035245 | HEATR1 |
| AMEX60DD011202 | SERPINA1.L[nr] |
| AMEX60DD020872 | MLST8[nr] |
| AMEX60DD048090 | DR999_PMT13034[nr]\|MFSD9[hs] |
| AMEX60DDU001026096 | AMEX60DDU001026096 |
| AMEX60DD013813 | AMEX60DD013813 |
| AMEX60DDU001031529 | LOC108700905[nr] |
| AMEX60DD035525 | N/A |
| AMEX60DD011855 | SIX4 |
| AMEX60DD042157 | MAP3K1 |
| AMEX60DD040581 | FAM135B |
| AMEX60DD042244 | AB205_0024100[nr]\|TRIM23[hs] |
| AMEX60DD023999 | VGLL4 |
| AMEX60DD043468 | ZDHHC21.L[nr]\|ZDHHC21[hs] |
| AMEX60DD035001 | WASF1 |
| AMEX60DDU001042086 | LOC102461666[nr] |
| AMEX60DD014263 | HDGFL2 |
| AMEX60DD045598 | GABRA4 |
| AMEX60DD037167 | AMEX60DD037167 |
| AMEX60DDU001005572 | AMEX60DDU001005572 |
| AMEX60DD051518 | UBXN10 |
| AMEX60DD012540 | AMEX60DD012540 |
| AMEX60DD048831 | AMEX60DD048831 |
| AMEX60DDU001013921 | LOC112545658[nr] |
| AMEX60DDU001011708 | AMEX60DDU001011708 |
| AMEX60DDU001024790 | AMEX60DDU001024790 |
| AMEX60DD011436 | AB205_0098810[nr]\|HGSNAT[hs] |
| AMEX60DD006256 | FAM107B |
| AMEX60DDU001033012 | AMEX60DDU001033012 |
| AMEX60DD047690 | MYO16 |
| AMEX60DD034254 | MOXD1 |
| AMEX60DD006732 | AMEX60DD006732 |
| AMEX60DD037924 | LOC114595149[nr] |
| AMEX60DDU001023313 | PARPI_0008284[nr] |
| AMEX60DD051861 | USP54 |
| AMEX60DDU001023307 | AMEX60DDU001023307 |
| AMEX60DD040601 | PTK2 |
| AMEX60DD050267 | CERCAM |
| AMEX60DDU001033103 | AMEX60DDU001033103 |

| | |
|---|---|
| AMEX60DD055195 | MFSD6 |
| AMEX60DD018370 | AMEX60DD018370 |
| AMEX60DDU001000586 | AMEX60DDU001000586 |
| AMEX60DD023864 | LOC101396674[nr]\|PXK[hs] |
| AMEX60DD052112 | AMEX60DD052112 |
| AMEX60DD037640 | CHM[nr]\|CHML[hs] |
| AMEX60DDU001015602 | AMEX60DDU001015602 |
| AMEX60DDU001025112 | AMEX60DDU001025112 |
| AMEX60DD054778 | LOC108707937[nr]\|ADORA2B[hs] |
| AMEX60DDU001017654 | LOC106702022[nr]\|LOC105377641[hs] |
| AMEX60DD015652 | CARMIL2 |
| AMEX60DD007390 | LOC112125563[nr]\|CABP2[hs] |
| AMEX60DDU001007395 | AMEX60DDU001007395 |
| AMEX60DD010575 | AMEX60DD010575 |
| AMEX60DD025282 | VEGFB[nr]\|VEGFA[hs] |
| AMEX60DDU001008763 | AMEX60DDU001008763 |
| AMEX60DD051042 | SSNA1.L[nr]\|SSNA1[hs] |
| AMEX60DD019597 | GSONMT00027580001[nr] |
| AMEX60DD026054 | LOC115460031[nr]\|CDK5R1[hs] |
| AMEX60DD020309 | ND5 |
| AMEX60DD034083 | AMEX60DD034083 |
| AMEX60DD049134 | LOC115092160[nr] |
| AMEX60DD026893 | AMEX60DD026893 |
| AMEX60DD005820 | RRAGC |
| AMEX60DD042049 | LOC108793494[nr] |
| AMEX60DD025365 | SLC3A2 |
| AMEX60DDU001037305 | AMEX60DDU001037305 |
| AMEX60DD035827 | KIF16B |
| AMEX60DD056507 | AMEX60DD056507 |
| AMEX60DD006711 | SPX1.L[nr]\|SPX[hs] |
| AMEX60DD001142 | LOC109290323[nr]\|SRRM4[hs] |
| AMEX60DD052245 | BMS1 |
| AMEX60DD016299 | DUSP8 |
| AMEX60DDU001002850 | AMEX60DDU001002850 |
| AMEX60DD029427 | AMEX60DD029427 |
| AMEX60DD055270 | COQ10B |
| AMEX60DD021394 | LOC113746826[nr] |
| AMEX60DD014426 | AMEX60DD014426 |
| AMEX60DD005789 | TMEM50A |
| AMEX60DDU001038311 | AMEX60DDU001038311 |
| AMEX60DD044683 | BDH2.L[nr]\|BDH2[hs] |
| AMEX60DD042266 | MAST4 |
| AMEX60DD019134 | KIAA1107[nr]\|BTBD8[hs] |
| AMEX60DD038884 | GFOD1[hs] |
| AMEX60DD053824 | NECTIN1 |

| | |
|---|---|
| AMEX60DD038632 | LOC115460222[nr]\|COX4I1[hs] |
| AMEX60DD008180 | MDM2 |
| AMEX60DD050182 | LOC103281788[nr] |
| AMEX60DD029235 | MGAT3 |
| AMEX60DD051204 | LOC113045270[nr] |
| AMEX60DD035296 | RYR2 |
| AMEX60DDU001026587 | AMEX60DDU001026587 |
| AMEX60DDU001038993 | AMEX60DDU001038993 |
| AMEX60DD054586 | SLC25A12 |
| AMEX60DDU001005192 | LOC104252985[nr]\|ME3[hs] |
| AMEX60DD054189 | RCC1L |
| AMEX60DDU001041242 | AMEX60DDU001041242 |
| AMEX60DD025429 | UBL4A |
| AMEX60DD042178 | AMEX60DD042178 |
| AMEX60DD004952 | LGR4 |
| AMEX60DDU001015681 | E1301_TTI003913[nr]\|LOC340211[hs] |
| AMEX60DD009209 | GNAI3 |
| AMEX60DD028191 | AMEX60DD028191 |
| AMEX60DDU001024235 | AMEX60DDU001024235 |
| AMEX60DDU001010349 | GM31606[nr]\|MIER2[hs] |
| AMEX60DDU001008513 | AMEX60DDU001008513 |
| AMEX60DD011771 | LYG2[hs] |
| AMEX60DDU001006976 | AR |
| AMEX60DDU001028696 | AMEX60DDU001028696 |
| AMEX60DD025974 | FLCN[nr] |
| AMEX60DD055951 | AMEX60DD055951 |
| AMEX60DD002189 | SCG2 |
| AMEX60DD041811 | CYTB |
| AMEX60DDU001013459 | AMEX60DDU001013459 |
| AMEX60DD025377 | GNG3 |
| AMEX60DDU001030235 | AMEX60DDU001030235 |
| AMEX60DD023291 | CCDC71 |
| AMEX60DD011696 | FOXN3 |
| AMEX60DDU001009917 | AMEX60DDU001009917 |
| AMEX60DD045467 | ZDHHC2 |
| AMEX60DD014947 | LOC102362835[nr]\|CHRNA7[hs] |
| AMEX60DD052664 | AMEX60DD052664 |
| AMEX60DDU001004477 | AMEX60DDU001004477 |
| AMEX60DDU001025619 | AMEX60DDU001025619 |
| AMEX60DDU001018335 | AMEX60DDU001018335 |
| AMEX60DD044125 | TBC1D2 |
| AMEX60DDU001030811 | AMEX60DDU001030811 |
| AMEX60DD029184 | DESI1 |
| AMEX60DDU001026011 | AMEX60DDU001026011 |
| AMEX60DDU001026250 | AMEX60DDU001026250 |

| | |
|---|---|
| AMEX60DD003159 | LOC115099612[nr]\|RTP3[hs] |
| AMEX60DDU001019761 | AMEX60DDU001019761 |
| AMEX60DD008184 | NUP107 |
| AMEX60DD046663 | LOC115460754[nr]\|PRDM9[hs] |
| AMEX60DD017205 | ATP2C2 |
| AMEX60DD050046 | XELAEV_18013934MG[nr] |
| AMEX60DD052532 | MINPP1 |
| AMEX60DD044352 | PALM2AKAP2 |
| AMEX60DD025668 | UBA1 |
| AMEX60DD051203 | KLHL17 |
| AMEX60DDU001039651 | PARPI_0014898[nr] |
| AMEX60DD017878 | AMEX60DD017878 |
| AMEX60DDU001021058 | LOC115567755[nr] |
| AMEX60DD028486 | SPNS1 |
| AMEX60DDU001019585 | AMEX60DDU001019585 |
| AMEX60DDU001037652 | AMEX60DDU001037652 |
| AMEX60DD024291 | SARS2 |
| AMEX60DD017974 | LOC115381268[nr] |
| AMEX60DD036409 | CCDC167 |
| AMEX60DD020622 | GPRC5B |
| AMEX60DD032519 | LOC115088269[nr] |
| AMEX60DDU001004241 | AMEX60DDU001004241 |
| AMEX60DDU001005513 | LOC104559529[nr]\|TUT4[hs] |
| AMEX60DDU001015114 | SLC25A24 |
| AMEX60DD005059 | SHANK2 |
| AMEX60DD028155 | GSS |
| AMEX60DD012960 | ACADVL |
| AMEX60DDU001027184 | AMEX60DDU001027184 |
| AMEX60DD044080 | MMRN1 |
| AMEX60DDU001015527 | AMEX60DDU001015527 |
| AMEX60DD034526 | SPAST |
| AMEX60DD002291 | AMEX60DD002291 |
| AMEX60DDU001008813 | LOC106702273[nr]\|ENV[hs] |
| AMEX60DDU001009742 | ZNF521 |
| AMEX60DD014425 | KLF16[nr]\|KLF13[hs] |
| AMEX60DDU001001383 | LOC113406115[nr] |
| AMEX60DD050349 | LOC115096938[nr]\|TOR1B[hs] |
| AMEX60DD052636 | IDE |
| AMEX60DD051513 | AMEX60DD051513 |
| AMEX60DD025115 | PACS1 |
| AMEX60DD026139 | AMEX60DD026139 |
| AMEX60DD022372 | AMEX60DD022372 |
| AMEX60DD017526 | CDH13 |
| AMEX60DD006121 | LOC108802115[nr]\|ZNF268[hs] |
| AMEX60DD032703 | SLC35F6 |

| | |
| --- | --- |
| AMEX60DD010491 | TNXB |
| AMEX60DDU001041611 | LOC106675605[nr] |
| AMEX60DD055659 | PARPI_0009973[nr]\|GAD1[hs] |
| AMEX60DDU001024856 | AMEX60DDU001024856 |
| AMEX60DD046107 | IMMT |
| AMEX60DD017962 | AMEX60DD017962 |
| AMEX60DD003540 | SNRPA1 |
| AMEX60DDU001040027 | AMEX60DDU001040027 |
| AMEX60DDU001031900 | ACY3 |
| AMEX60DD048815 | FBXL3 |
| AMEX60DD031125 | GW7_20865[nr]\|PITPNC1[hs] |
| AMEX60DD051709 | WDR3[nr] |
| AMEX60DD032602 | EMILIN1 |
| AMEX60DD011805 | ARG2 |
| AMEX60DDU001005187 | AMEX60DDU001005187 |
| AMEX60DD049068 | AKAP11 |
| AMEX60DDU001030081 | AMEX60DDU001030081 |
| AMEX60DD037049 | AMEX60DD037049 |
| AMEX60DDU001035446 | AMEX60DDU001035446 |
| AMEX60DD024279 | LOC112110574[nr] |
| AMEX60DD004410 | LOC115388170[nr]\|TMEM80[hs] |
| AMEX60DD034740 | LOC114595149[nr] |
| AMEX60DD054321 | NIPSNAP2 |
| AMEX60DD011398 | AMEX60DD011398 |
| AMEX60DD013490 | REEP6 |
| AMEX60DD051280 | AMEX60DD051280 |
| AMEX60DD044335 | LOC108713839[nr]\|HACD4[hs] |
| AMEX60DDU001000169 | LOC106702273[nr]\|ENV[hs] |
| AMEX60DD034055 | AMEX60DD034055 |
| AMEX60DDU001003410 | AMEX60DDU001003410 |
| AMEX60DDU001031456 | AMEX60DDU001031456 |
| AMEX60DDU001029134 | AMEX60DDU001029134 |
| AMEX60DDU001004861 | AMEX60DDU001004861 |
| AMEX60DD016513 | AMEX60DD016513 |
| AMEX60DD012819 | LOC115458021[nr] |
| AMEX60DD009748 | N/A |
| AMEX60DD008262 | LOC104012646[nr]\|LOC107985021[hs] |
| AMEX60DDU001005478 | AMEX60DDU001005478 |
| AMEX60DD048242 | BCLAF3 |
| AMEX60DD046754 | ZNF300[nr]\|ZNF268[hs] |
| AMEX60DDU001002638 | AMEX60DDU001002638 |
| AMEX60DD027545 | TGM5.L[nr]\|TGM5[hs] |
| AMEX60DD043513 | LOC114150198[nr]\|ENV[hs] |
| AMEX60DD034242 | LOC112112431[nr] |
| AMEX60DDU001038387 | LOC106543065[nr]\|SLC7A14[hs] |

| | |
|---|---|
| AMEX60DD055534 | LSS[nr] |
| AMEX60DD042265 | AMEX60DD042265 |
| AMEX60DD028670 | AMEX60DD028670 |
| AMEX60DD029305 | AMEX60DD029305 |
| AMEX60DDU001007959 | AMEX60DDU001007959 |
| AMEX60DDU001005159 | GSONMT00027580001[nr] |
| AMEX60DDU001020972 | LOC108797154[nr] |
| AMEX60DD002567 | LOC105357518[nr] |
| AMEX60DDU001007314 | D9C73_028124[nr] |
| AMEX60DD028813 | GR[nr]\|NR3C1[hs] |
| AMEX60DD007266 | LOC106702022[nr] |
| AMEX60DD021572 | GSONMT00027580001[nr] |
| AMEX60DD013413 | AMEX60DD013413 |
| AMEX60DD014828 | AMEX60DD014828 |
| AMEX60DD005418 | AMEX60DD005418 |
| AMEX60DD006828 | AMEX60DD006828 |
| AMEX60DD017934 | AMEX60DD017934 |
| AMEX60DD039286 | AMEX60DD039286 |
| AMEX60DD055957 | AMEX60DD055957 |
| AMEX60DDU001031491 | AMEX60DDU001031491 |
| AMEX60DD042201 | SMIM15[hs] |
| AMEX60DDU001003962 | AMEX60DDU001003962 |
| AMEX60DD040048 | OSGIN2 |
| AMEX60DD054959 | BZW1 |
| AMEX60DDU001019434 | AMEX60DDU001019434 |
| AMEX60DDU001023051 | ROHU_016906[nr] |
| AMEX60DDU001006788 | LOC102443440[nr]\|SSUH2[hs] |
| AMEX60DDU001007039 | AMEX60DDU001007039 |
| AMEX60DD005503 | LOC115479748[nr]\|CCN2[hs] |
| AMEX60DDU001014126 | LOC112545447[nr] |
| AMEX60DD030078 | GRIA1 |
| AMEX60DD000683 | ATXN2 |
| AMEX60DD032418 | LOC115094349[nr] |
| AMEX60DD051912 | SGPL1 |
| AMEX60DD034540 | PDCD2 |
| AMEX60DDU001039282 | UY3_09717[nr] |
| AMEX60DD030052 | SGCD |
| AMEX60DD049962 | FAM160A2 |
| AMEX60DDU001005878 | AMEX60DDU001005878 |
| AMEX60DD042697 | EFNA5 |
| AMEX60DD046790 | U2AF1 |
| AMEX60DD023589 | LRRN1 |
| AMEX60DDU001025265 | AMEX60DDU001025265 |
| AMEX60DD019029 | SSX2IP[nr]\|KIAA0923[hs] |
| AMEX60DDU001010828 | NEWT[nr]\|HES1[hs] |

| | |
|---|---|
| AMEX60DD036477 | XPO5 |
| AMEX60DDU001016192 | AMEX60DDU001016192 |
| AMEX60DD048433 | CRYBG3 |
| AMEX60DD049706 | DR999_PMT02280[nr]\|KCTD14[hs] |
| AMEX60DDU001036486 | LOC113138288[nr] |
| AMEX60DDU001040524 | SHISAL2B |
| AMEX60DD015567 | TSNAXIP1 |
| AMEX60DDU001002744 | KDM4B |
| AMEX60DDU001000305 | LOC104837616[nr]\|PI4K2B[hs] |
| AMEX60DDU001017402 | AMEX60DDU001017402 |
| AMEX60DDU001002515 | LOC102461666[nr] |
| AMEX60DD049071 | AMEX60DD049071 |
| AMEX60DD045779 | AMEX60DD045779 |
| AMEX60DD004053 | BNIP2 |
| AMEX60DD052094 | LOC115125240[nr]\|C1ORF50[hs] |
| AMEX60DD005706 | PDIK1L |
| AMEX60DD041701 | IER3IP1 |
| AMEX60DD031463 | MRPL12 |
| AMEX60DD031478 | P4HB[nr] |
| AMEX60DD014951 | CELF3 |
| AMEX60DDU001035910 | AMEX60DDU001035910 |
| AMEX60DD004422 | CRACR2B |
| AMEX60DD025559 | SLC6A8 |
| AMEX60DD007908 | ARSA |
| AMEX60DDU001016084 | AMEX60DDU001016084 |
| AMEX60DD010632 | AMEX60DD010632 |
| AMEX60DDU001030634 | AMEX60DDU001030634 |
| AMEX60DD030124 | RBM22 |
| AMEX60DDU001011191 | AMEX60DDU001011191 |
| AMEX60DD030448 | LOC113405169[nr]\|SLC25A38[hs] |
| AMEX60DDU001008712 | AMEX60DDU001008712 |
| AMEX60DD024342 | AMEX60DD024342 |
| AMEX60DD044249 | LOC115129373[nr] |
| AMEX60DD053523 | IGSF9B[nr] |
| AMEX60DDU001025506 | AMEX60DDU001025506 |
| AMEX60DD012228 | PSMA6 |
| AMEX60DD040788 | ROHU_019343[nr]\|ENV[hs] |
| AMEX60DD000048 | AACS |
| AMEX60DD025387 | AMEX60DD025387 |
| AMEX60DDU001021142 | AMEX60DDU001021142 |
| AMEX60DDU001004437 | AMEX60DDU001004437 |
| AMEX60DD010301 | STARD3 |
| AMEX60DD038980 | AMEX60DD038980 |
| AMEX60DD023133 | AMEX60DD023133 |
| AMEX60DD033906 | FUT9 |

| | |
| --- | --- |
| AMEX60DD031320 | AMEX60DD031320 |
| AMEX60DD013921 | YJEFN3 |
| AMEX60DD029182 | CSDC2.L[nr]\|CSDC2[hs] |
| AMEX60DD046762 | ZNF420[nr]\|HCG_1782854[hs] |
| AMEX60DD012061 | LOC115090145[nr]\|FNTB[hs] |
| AMEX60DDU001015447 | PARPI_0013120[nr] |
| AMEX60DDU001035090 | LOC102461666[nr] |
| AMEX60DD009592 | LOC108786771[nr]\|PABPN1[hs] |
| AMEX60DD026055 | PTPN23 |
| AMEX60DD012212 | SPTSSA |
| AMEX60DD044537 | NAP1L1.S[nr] |
| AMEX60DDU001036481 | AMEX60DDU001036481 |
| AMEX60DD007663 | LOC115477839[nr]\|METTL25[hs] |
| AMEX60DD019065 | AMEX60DD019065 |
| AMEX60DD007361 | UBE2L6[nr] |
| AMEX60DD014226 | DPP9 |
| AMEX60DD028524 | LOC115476198[nr]\|ST3GAL2[hs] |
| AMEX60DD008981 | AMEX60DD008981 |
| AMEX60DD047748 | LOC112547415[nr] |
| AMEX60DDU001018490 | AMEX60DDU001018490 |
| AMEX60DD032762 | AMEX60DD032762 |
| AMEX60DDU001036510 | AMEX60DDU001036510 |
| AMEX60DDU001035268 | AMEX60DDU001035268 |
| AMEX60DD054489 | PRDM9 |
| AMEX60DD020709 | FAM20C |
| AMEX60DDU001019448 | LOC106702273[nr]\|ENV[hs] |
| AMEX60DD017395 | LIG1 |
| AMEX60DD051826 | PARPI_0022498[nr] |
| AMEX60DD007064 | LARGE1 |
| AMEX60DDU001011753 | AMEX60DDU001011753 |
| AMEX60DD011730 | LRR1 |
| AMEX60DD013214 | AMEX60DD013214 |
| AMEX60DD041970 | C7 |
| AMEX60DD037669 | LOC100130764[hs] |
| AMEX60DD028016 | ELOB |
| AMEX60DD034192 | LOC102371746[nr] |
| AMEX60DDU001028105 | AMEX60DDU001028105 |
| AMEX60DD043782 | AMEX60DD043782 |
| AMEX60DD042451 | MCCC2 |
| AMEX60DD010475 | LOC113746826[nr]\|EGFL8[hs] |
| AMEX60DD014948 | N/A |
| AMEX60DD040144 | C1H8ORF37[nr]\|C8ORF37[hs] |
| AMEX60DD026321 | ARHGEF5 |
| AMEX60DD025175 | AMEX60DD025175 |
| AMEX60DD010138 | TNS4[nr] |

| | |
| --- | --- |
| AMEX60DD031617 | AMEX60DD031617 |
| AMEX60DD003621 | SPATA5L1 |
| AMEX60DD006409 | LHFPL3 |
| AMEX60DD025100 | TMEM151A[nr]\|TMEM151B[hs] |
| AMEX60DD024598 | LOC115480442[nr] |
| AMEX60DD036169 | AIDA |
| AMEX60DDU001022723 | AMEX60DDU001022723 |
| AMEX60DDU001015758 | AMEX60DDU001015758 |
| AMEX60DD051563 | CAMTA1 |
| AMEX60DD032249 | LOC114763647[nr]\|ZNF208[hs] |
| AMEX60DDU001013131 | AMEX60DDU001013131 |
| AMEX60DD053610 | AMEX60DD053610 |
| AMEX60DD010358 | AMEX60DD010358 |
| AMEX60DDU001013694 | ROHU_034995[nr]\|H3-3A[hs] |
| AMEX60DD018386 | CNN3 |
| AMEX60DD008884 | LOC106541085[nr]\|CYP2A13[hs] |
| AMEX60DD000650 | CAMKK2 |
| AMEX60DD030380 | LOC103177306[nr] |
| AMEX60DD007334 | ALDOB[hs] |
| AMEX60DD003333 | GDPGP1 |
| AMEX60DDU001036829 | AMEX60DDU001036829 |
| AMEX60DDU001000583 | AMEX60DDU001000583 |
| AMEX60DD023383 | RPUSD3 |
| AMEX60DD017440 | SYT5.L[nr]\|SYT1[hs] |
| AMEX60DD041223 | LOC115381268[nr] |
| AMEX60DDU001002598 | AMEX60DDU001002598 |
| AMEX60DD030462 | AMEX60DD030462 |
| AMEX60DD027721 | SH3TC2 |
| AMEX60DD038515 | CAP2 |
| AMEX60DD014169 | AP1M1 |
| AMEX60DDU001024060 | AMEX60DDU001024060 |
| AMEX60DD025757 | UGT2A1[hs] |
| AMEX60DD027095 | LOC115634860[nr] |
| AMEX60DD008608 | PKP1 |
| AMEX60DD055282 | EHHADH |
| AMEX60DDU001022468 | AMEX60DDU001022468 |
| AMEX60DD035034 | LOC115363676[nr] |
| AMEX60DDU001030684 | AMEX60DDU001030684 |
| AMEX60DD004276 | N339_00947[nr]\|RASGRF1[hs] |
| AMEX60DD047990 | AMEX60DD047990 |
| AMEX60DD011828 | AMEX60DD011828 |
| AMEX60DDU001011535 | AMEX60DDU001011535 |
| AMEX60DDU001033864 | AMEX60DDU001033864 |
| AMEX60DDU001034788 | OSBPL10 |
| AMEX60DD020577 | LOC106601999[nr]\|ABCC1[hs] |

| | |
|---|---|
| AMEX60DD022244 | AMEX60DD022244 |
| AMEX60DDU001021397 | AMEX60DDU001021397 |
| AMEX60DD037129 | AMMECR1 |
| AMEX60DD053059 | LOC115095960[nr]\|SORCS1[hs] |
| AMEX60DD035049 | DHX57 |
| AMEX60DD038686 | MRPL36[nr] |
| AMEX60DDU001021768 | AMEX60DDU001021768 |
| AMEX60DDU001025819 | AMEX60DDU001025819 |
| AMEX60DD053856 | NLRX1 |
| AMEX60DDU001012363 | AMEX60DDU001012363 |
| AMEX60DDU001021457 | AMEX60DDU001021457 |
| AMEX60DD007740 | YEATS4 |
| AMEX60DD038338 | TXNDC5 |
| AMEX60DD045464 | CNOT7 |
| AMEX60DD009714 | MYL4 |
| AMEX60DD038739 | UBE2QL1 |
| AMEX60DDU001003156 | LOC102568457[nr]\|WASF3[hs] |
| AMEX60DD053254 | PRLHR |
| AMEX60DD030609 | RAB40B |
| AMEX60DD034305 | RGS17 |
| AMEX60DD005184 | LOC104539685[nr]\|ACCS[hs] |
| AMEX60DD042993 | LOC102356861[nr]\|MFSD14B[hs] |
| AMEX60DD032614 | AMEX60DD032614 |
| AMEX60DD010016 | RETREG3 |
| AMEX60DD033603 | AMEX60DD033603 |
| AMEX60DDU001000271 | RFTN1 |
| AMEX60DDU001028158 | AMEX60DDU001028158 |
| AMEX60DD053739 | LOC114651557[nr] |
| AMEX60DD019524 | DHCR24 |
| AMEX60DD045628 | TMEM33[hs] |
| AMEX60DD010399 | LOC101953501[nr] |
| AMEX60DDU001022102 | AMEX60DDU001022102 |
| AMEX60DD010133 | KRT222 |
| AMEX60DD032749 | PTRHD1 |
| AMEX60DD036750 | LOC115464621[nr]\|ZNF850[hs] |
| AMEX60DD032573 | CAD |
| AMEX60DD056310 | IHH[hs] |
| AMEX60DD017381 | AMEX60DD017381 |
| AMEX60DD020683 | SUN1 |
| AMEX60DD017313 | LOC112547860[nr] |
| AMEX60DD024728 | DACT3 |
| AMEX60DD013093 | KCNAB3[nr]\|KCNAB1[hs] |
| AMEX60DD028186 | AMEX60DD028186 |
| AMEX60DDU001031777 | LOC115100255[nr] |
| AMEX60DD042737 | SLC25A46 |

| | |
| --- | --- |
| AMEX60DD003972 | AMEX60DD003972 |
| AMEX60DD021272 | AMEX60DD021272 |
| AMEX60DD026802 | AMEX60DD026802 |
| AMEX60DD053226 | AMEX60DD053226 |
| AMEX60DD043948 | FBXO10 |
| AMEX60DDU001004809 | DPX16_12726[nr] |
| AMEX60DDU001033543 | AMEX60DDU001033543 |
| AMEX60DD015832 | BRD7 |
| AMEX60DDU001037458 | AMEX60DDU001037458 |
| AMEX60DD036246 | XDH |
| AMEX60DDU001008982 | AMEX60DDU001008982 |
| AMEX60DD039818 | ARMC1 |
| AMEX60DD021631 | LMBR1 |
| AMEX60DDU001008532 | AMEX60DDU001008532 |
| AMEX60DD056506 | LOC115478996[nr] |
| AMEX60DDU001019842 | D9C73_028047[nr] |
| AMEX60DDU001011100 | AMEX60DDU001011100 |
| AMEX60DDU001028879 | LOC114595135[nr]\|ZNF850[hs] |
| AMEX60DD030495 | LOC104079306[nr]\|XPNPEP3[hs] |
| AMEX60DD051523 | AMEX60DD051523 |
| AMEX60DD051525 | AMEX60DD051525 |
| AMEX60DD025246 | PARPI_0017361[nr]\|SF1[hs] |
| AMEX60DD026042 | AMEX60DD026042 |
| AMEX60DD002409 | AMEX60DD002409 |
| AMEX60DD009688 | EOD39_8672[nr]\|ASIC2[hs] |
| AMEX60DDU001025829 | AMEX60DDU001025829 |
| AMEX60DD038443 | AMEX60DD038443 |
| AMEX60DD037911 | FBXL2[nr] |
| AMEX60DD011063 | LOC115477099[nr] |
| AMEX60DD000608 | KNTC1 |
| AMEX60DD046176 | KNTC1 |
| AMEX60DD026128 | LOC101884733[nr] |
| AMEX60DDU001005222 | D9C73_028124[nr] |
| AMEX60DD014751 | PARPI_0015802[nr]\|ERV3-2[hs] |
| AMEX60DD010754 | HSP70[nr]\|HSPA8[hs] |
| AMEX60DDU001024864 | PARPI_0015651[nr] |
| AMEX60DDU001011451 | AMEX60DDU001011451 |
| AMEX60DD035009 | AMEX60DD035009 |
| AMEX60DDU001039822 | AMEX60DDU001039822 |
| AMEX60DD053870 | CCDC84 |
| AMEX60DD004949 | BDNF[hs] |
| AMEX60DD040121 | VIRMA |
| AMEX60DD045931 | AMEX60DD045931 |
| AMEX60DDU001021824 | LOC112543511[nr] |
| AMEX60DDU001003714 | AMEX60DDU001003714 |

| | |
|---|---|
| AMEX60DD053032 | LOC114019021[nr]\|CFAP43[hs] |
| AMEX60DD044952 | TBC1D9 |
| AMEX60DD033951 | RRAGD |
| AMEX60DDU001031592 | AMEX60DDU001031592 |
| AMEX60DD024385 | LOC115100954[nr]\|SNAP25[hs] |
| AMEX60DD054095 | MRPS23[nr] |
| AMEX60DDU001013874 | AMEX60DDU001013874 |
| AMEX60DDU001036642 | AMEX60DDU001036642 |
| AMEX60DD045818 | LDB2 |
| AMEX60DD009619 | LOC103278924[nr] |
| AMEX60DD008226 | AMEX60DD008226 |
| AMEX60DD031902 | LOC114865611[nr]\|ERV3-2[hs] |
| AMEX60DD022134 | ADAM22 |
| AMEX60DDU001020932 | LOC115477460[nr] |
| AMEX60DD038681 | CDH12 |
| AMEX60DD051543 | NBL1[nr] |
| AMEX60DD045048 | AMEX60DD045048 |
| AMEX60DD013278 | D9C73_028119[nr] |
| AMEX60DD002056 | CHST2[nr] |
| AMEX60DD036527 | TMEM151B |
| AMEX60DD023960 | LOC115472657[nr]\|BTG1[hs] |
| AMEX60DD056142 | TMEM177 |
| AMEX60DDU001042117 | AMEX60DDU001042117 |
| AMEX60DD006080 | MLP[nr] |
| AMEX60DD028820 | FGF1[nr] |
| AMEX60DDU001015893 | AMEX60DDU001015893 |
| AMEX60DD045095 | PLRG1 |
| AMEX60DDU001040870 | AMEX60DDU001040870 |
| AMEX60DD048826 | UCHL3.L[nr]\|UCHL3[hs] |
| AMEX60DDU001018792 | AMEX60DDU001018792 |
| AMEX60DD012816 | LOC115458290[nr]\|ZAN[hs] |
| AMEX60DD033235 | MTHFS |
| AMEX60DDU001028226 | LOC115460730[nr]\|LOC340211[hs] |
| AMEX60DDU001037139 | AMEX60DDU001037139 |
| AMEX60DD051438 | NPHP4 |
| AMEX60DD040737 | GPAA1 |
| AMEX60DDU001025404 | AMEX60DDU001025404 |
| AMEX60DD002679 | SRSF7 |
| AMEX60DD009047 | LEMD1[nr]\|TMPO[hs] |
| AMEX60DD049934 | LOC112546540[nr]\|KIAA1702[hs] |
| AMEX60DD005326 | CELF1 |
| AMEX60DD048129 | ASMTL |
| AMEX60DD014121 | AMEX60DD014121 |
| AMEX60DD011856 | LOC109101717[nr]\|SIX1[hs] |
| AMEX60DDU001020790 | AMEX60DDU001020790 |

| | |
| --- | --- |
| AMEX60DDU001032047 | LOC112844208[nr] |
| AMEX60DD021396 | CRY-DASH.L[nr]\|CRY1[hs] |
| AMEX60DD045428 | FAT1 |
| AMEX60DDU001021952 | AMEX60DDU001021952 |
| AMEX60DDU001027824 | LOC111948367[nr] |
| AMEX60DD022534 | LEAP2[nr] |
| AMEX60DDU001029364 | AMEX60DDU001029364 |
| AMEX60DDU001012441 | AMEX60DDU001012441 |
| AMEX60DDU001002606 | AMEX60DDU001002606 |
| AMEX60DD029649 | SCN8A |
| AMEX60DD033637 | AMEX60DD033637 |
| AMEX60DD044826 | AMEX60DD044826 |
| AMEX60DD012717 | SRRT |
| AMEX60DDU001018331 | D9C73_028124[nr] |
| AMEX60DD034244 | AMEX60DD034244 |
| AMEX60DD027186 | LOC114047093[nr]\|BCL2L1[hs] |
| AMEX60DD043910 | AMEX60DD043910 |
| AMEX60DD047113 | AMEX60DD047113 |
| AMEX60DD013644 | PALM |
| AMEX60DDU001009900 | AMEX60DDU001009900 |
| AMEX60DD033787 | AMEX60DD033787 |
| AMEX60DDU001041223 | LOC115791283[nr] |
| AMEX60DDU001024148 | AMEX60DDU001024148 |
| AMEX60DDU001025132 | LOC112843268[nr] |
| AMEX60DD011382 | AMEX60DD011382 |
| AMEX60DDU001022810 | AMEX60DDU001022810 |
| AMEX60DD010084 | JUP |
| AMEX60DDU001032023 | LOC112547415[nr] |
| AMEX60DD055798 | MARCHF7 |
| AMEX60DD042413 | ARHGEF28 |
| AMEX60DDU001039427 | AMEX60DDU001039427 |
| AMEX60DDU001028243 | AMEX60DDU001028243 |
| AMEX60DD023756 | AMEX60DD023756 |
| AMEX60DD023096 | AMEX60DD023096 |
| AMEX60DD028423 | LOC102353586[nr]\|ADPRH[hs] |
| AMEX60DD009656 | AMEX60DD009656 |
| AMEX60DD028374 | YPEL3 |
| AMEX60DD055016 | RAPH1 |
| AMEX60DDU001003911 | AMEX60DDU001003911 |
| AMEX60DD011666 | PSMC1 |
| AMEX60DD046648 | LOC115281212[nr]\|ZNF268[hs] |
| AMEX60DDU001023471 | AMEX60DDU001023471 |
| AMEX60DDU001012516 | AMEX60DDU001012516 |
| AMEX60DDU001025772 | AMEX60DDU001025772 |
| AMEX60DD043558 | LOC115088857[nr]\|HARBI1[hs] |

| | |
|---|---|
| AMEX60DDU001034241 | AMEX60DDU001034241 |
| AMEX60DD017117 | ROHU_037153[nr] |
| AMEX60DDU001032571 | AMEX60DDU001032571 |
| AMEX60DD014239 | AMEX60DD014239 |
| AMEX60DDU001000647 | AMEX60DDU001000647 |
| AMEX60DDU001006056 | AMEX60DDU001006056 |
| AMEX60DD021591 | AMEX60DD021591 |
| AMEX60DD017169 | AMEX60DD017169 |
| AMEX60DDU001029425 | AMEX60DDU001029425 |
| AMEX60DD053884 | AMEX60DD053884 |
| AMEX60DD036679 | AMEX60DD036679 |
| AMEX60DD006498 | FGD4 |
| AMEX60DDU001025335 | AMEX60DDU001025335 |
| AMEX60DDU001037300 | AMEX60DDU001037300 |
| AMEX60DDU001009449 | LOC106705729[nr] |
| AMEX60DD030968 | EPN3 |
| AMEX60DD045070 | LOC115370421[nr] |
| AMEX60DD032453 | AMEX60DD032453 |
| AMEX60DDU001014210 | AMEX60DDU001014210 |
| AMEX60DD031022 | PCTP |
| AMEX60DD046782 | LOC113406499[nr]\|RRP1B[hs] |
| AMEX60DD016350 | N/A |
| AMEX60DDU001032334 | AMEX60DDU001032334 |
| AMEX60DDU001018828 | LOC108894871[nr]\|SMAD3[hs] |
| AMEX60DD005567 | AMEX60DD005567 |
| AMEX60DD040982 | LOC105942631[nr]\|ZNF25[hs] |
| AMEX60DD040756 | AMEX60DD040756 |
| AMEX60DD056055 | PARP14 |
| AMEX60DDU001011347 | AMEX60DDU001011347 |
| AMEX60DD049537 | AMEX60DD049537 |
| AMEX60DDU001018778 | AMEX60DDU001018778 |
| AMEX60DD025336 | AMEX60DD025336 |
| AMEX60DDU001003282 | AMEX60DDU001003282 |
| AMEX60DD006526 | AMEX60DD006526 |
| AMEX60DD052238 | E1301_TTI015688[nr] |
| AMEX60DDU001023254 | AMEX60DDU001023254 |
| AMEX60DDU001029269 | AMEX60DDU001029269 |
| AMEX60DD042230 | AMEX60DD042230 |
| AMEX60DD045318 | AB205_0036190[nr]\|WDR17[hs] |
| AMEX60DDU001024195 | LOC112546943[nr] |
| AMEX60DDU001041998 | AMEX60DDU001041998 |
| AMEX60DDU001040338 | AMEX60DDU001040338 |
| AMEX60DDU001003370 | AMEX60DDU001003370 |
| AMEX60DDU001025928 | AMEX60DDU001025928 |
| AMEX60DD012322 | LOC111559199[nr] |

| | |
|---|---|
| AMEX60DD051685 | DR999_PMT04938[nr]\|PLA2G12B[hs] |
| AMEX60DD028158 | LOC108803653[nr]\|ZNF544[hs] |
| AMEX60DDU001001510 | AMEX60DDU001001510 |
| AMEX60DDU001041565 | AMEX60DDU001041565 |
| AMEX60DD001858 | LOC108717042[nr]\|KCNAB1[hs] |
| AMEX60DD033362 | TMEM18 |
| AMEX60DD026303 | LOC108278694[nr]\|VMO1[hs] |
| AMEX60DD037995 | PDE1C |
| AMEX60DD033647 | HTR1B |
| AMEX60DD018584 | AMEX60DD018584 |
| AMEX60DD026507 | AMEX60DD026507 |
| AMEX60DD050426 | AMEX60DD050426 |
| AMEX60DD054568 | TXNDC17 |
| AMEX60DDU001039675 | AMEX60DDU001039675 |
| AMEX60DDU001008335 | AMEX60DDU001008335 |
| AMEX60DD035074 | BAF-L.L[nr]\|BANF1[hs] |
| AMEX60DDU001024221 | LOC111836348[nr] |
| AMEX60DDU001011053 | AMEX60DDU001011053 |
| AMEX60DD029768 | DDIT3 |
| AMEX60DD005356 | LOC112545207[nr] |
| AMEX60DDU001009251 | AMEX60DDU001009251 |
| AMEX60DD024446 | CDKN2AIPNL.S[nr]\|CDKN2AIPNL[hs] |
| AMEX60DD025108 | RAB1B[nr]\|RAB1A[hs] |
| AMEX60DD043787 | THAP1 |
| AMEX60DDU001001697 | AMEX60DDU001001697 |
| AMEX60DDU001020768 | AMEX60DDU001020768 |
| AMEX60DD005287 | CKAP5 |
| AMEX60DD032169 | CLPP |
| AMEX60DD037323 | IDS |
| AMEX60DDU001016325 | AMEX60DDU001016325 |
| AMEX60DDU001009355 | AMEX60DDU001009355 |
| AMEX60DDU001022711 | AMEX60DDU001022711 |
| AMEX60DD037569 | LPAR4 |
| AMEX60DD043978 | AMEX60DD043978 |
| AMEX60DD052281 | LOC115095608[nr]\|SPEF1[hs] |
| AMEX60DD008873 | SLC16A1 |
| AMEX60DD051733 | AMEX60DD051733 |
| AMEX60DD024556 | RAB4B |
| AMEX60DD042736 | AMEX60DD042736 |
| AMEX60DDU001009727 | AMEX60DDU001009727 |
| AMEX60DD045638 | UCHL1[hs] |
| AMEX60DD030123 | DCTN4 |
| AMEX60DD027026 | OPRL1[hs] |
| AMEX60DDU001038652 | AMEX60DDU001038652 |
| AMEX60DDU001005778 | PARPI_0013120[nr] |

| | |
| --- | --- |
| AMEX60DDU001022749 | GSONMT00055939001[nr]\|LOC100130764[hs] |
| AMEX60DD053916 | BACE1[nr] |
| AMEX60DD007816 | CAPS2 |
| AMEX60DD031760 | LOC115081196[nr]\|LRRC8D[hs] |
| AMEX60DD007888 | LOC106705860[nr] |
| AMEX60DD000102 | M959_06098[nr] |
| AMEX60DD000003 | LOC101953204[nr]\|ZNF850[hs] |
| AMEX60DDU001015327 | D4764_22G0007020[nr] |
| AMEX60DDU001028392 | LOC106702273[nr]\|ENV[hs] |
| AMEX60DD035703 | GPCPD1 |
| AMEX60DD006295 | N301_12105[nr] |
| AMEX60DD040899 | AMEX60DD040899 |
| AMEX60DDU001023314 | PARPI_0008284[nr] |
| AMEX60DD024397 | LOC115073315[nr]\|TSPAN15[hs] |
| AMEX60DD045610 | GNPDA1[nr]\|GNPDA2[hs] |
| AMEX60DD034050 | AMEX60DD034050 |
| AMEX60DD047366 | CCT8 |
| AMEX60DDU001028340 | PARPI_0003989[nr] |
| AMEX60DDU001000061 | PARPI_0002358[nr] |
| AMEX60DD023323 | WDR6 |
| AMEX60DD020141 | ZNF300[nr] |
| AMEX60DDU001011064 | AMEX60DDU001011064 |
| AMEX60DD051188 | ENO1 |
| AMEX60DD042622 | AMEX60DD042622 |
| AMEX60DDU001010453 | AMEX60DDU001010453 |
| AMEX60DD039154 | LOC115476426[nr] |
| AMEX60DD053827 | AMEX60DD053827 |
| AMEX60DDU001014895 | AMEX60DDU001014895 |
| AMEX60DD015447 | LRRC29 |
| AMEX60DD053028 | SFR1 |
| AMEX60DD027913 | CDC23 |
| AMEX60DDU001020716 | AMEX60DDU001020716 |
| AMEX60DD019482 | AMEX60DD019482 |
| AMEX60DDU001031964 | AMEX60DDU001031964 |
| AMEX60DDU001015253 | LOC115424882[nr] |
| AMEX60DDU001036998 | AMEX60DDU001036998 |
| AMEX60DD056152 | CNTNAP5 |
| AMEX60DD002522 | RAB11FIP1.S[nr]\|RAB11FIP1[hs] |
| AMEX60DDU001006098 | AMEX60DDU001006098 |
| AMEX60DDU001001940 | AMEX60DDU001001940 |
| AMEX60DDU001023850 | LOC101542680[nr]\|ZNF84[hs] |
| AMEX60DDU001020498 | AMEX60DDU001020498 |
| AMEX60DD028771 | JAKMIP2 |
| AMEX60DD029003 | NME5.L[nr]\|NME5[hs] |
| AMEX60DD010951 | LOC112543511[nr] |

| | |
|---|---|
| AMEX60DD034462 | THUMPD2 |
| AMEX60DDU001022244 | AMEX60DDU001022244 |
| AMEX60DD001573 | PLD1 |
| AMEX60DD031707 | GIPC1 |
| AMEX60DD054976 | TMEM237 |
| AMEX60DD043630 | LOC115094265[nr]\|ZNF12[hs] |
| AMEX60DD054580 | AMEX60DD054580 |
| AMEX60DDU001028522 | AMEX60DDU001028522 |
| AMEX60DDU001030197 | AMEX60DDU001030197 |
| AMEX60DD015953 | HAUS5 |
| AMEX60DD006974 | BCL2L14 |
| AMEX60DDU001010294 | AMEX60DDU001010294 |
| AMEX60DD035487 | RALGAPA2[nr] |
| AMEX60DDU001008521 | AMEX60DDU001008521 |
| AMEX60DD009918 | A6R68_10252[nr]\|LSM12[hs] |
| AMEX60DD052232 | PPIF |
| AMEX60DD008913 | LOC103067754[nr]\|ST7[hs] |
| AMEX60DDU001028126 | AMEX60DDU001028126 |
| AMEX60DD047329 | SYNJ1 |
| AMEX60DD013147 | AMEX60DD013147 |
| AMEX60DD020277 | AMEX60DD020277 |
| AMEX60DD024471 | N/A |
| AMEX60DD029853 | SMARCD1 |
| AMEX60DDU001009053 | DHX36.S[nr] |
| AMEX60DD021282 | AMEX60DD021282 |
| AMEX60DD026197 | CYTB |
| AMEX60DDU001012240 | LOC108698892[nr] |
| AMEX60DD034263 | MED23 |
| AMEX60DDU001016883 | AMEX60DDU001016883 |
| AMEX60DDU001031030 | AMEX60DDU001031030 |
| AMEX60DD043340 | AMEX60DD043340 |
| AMEX60DD046384 | LOC110534424[nr]\|TRIM39[hs] |
| AMEX60DD041109 | RPSA.S[nr]\|RPSA[hs] |
| AMEX60DD040211 | RNF19A |
| AMEX60DD001803 | PPM1L |
| AMEX60DD006508 | PACSIN2 |
| AMEX60DD033038 | AMEX60DD033038 |
| AMEX60DD038538 | LOC115096209[nr]\|HARBI1[hs] |
| AMEX60DD008809 | MAPK13[nr]\|BRD1[hs] |
| AMEX60DD052764 | BCCIP |
| AMEX60DD007879 | LOC113408961[nr]\|CHKB-CPT1B[hs] |
| AMEX60DD015284 | VAT1L |
| AMEX60DD041587 | MYORG |
| AMEX60DD008693 | STK38[nr] |
| AMEX60DDU001012477 | AMEX60DDU001012477 |

| | |
| --- | --- |
| AMEX60DDU001016687 | AMEX60DDU001016687 |
| AMEX60DDU001029601 | LOC111194299[nr] |
| AMEX60DD010364 | LOC115080171[nr]\|BTN3A3[hs] |
| AMEX60DD036887 | DLG3[nr] |
| AMEX60DDU001031015 | AMEX60DDU001031015 |
| AMEX60DDU001012119 | LOC106702273[nr]\|ENV[hs] |
| AMEX60DD025346 | NXF1 |
| AMEX60DD036715 | PARP4[nr] |
| AMEX60DDU001027468 | LOC102210904[nr] |
| AMEX60DDU001018756 | AMEX60DDU001018756 |
| AMEX60DDU001012711 | AMEX60DDU001012711 |
| AMEX60DD007288 | AMEX60DD007288 |
| AMEX60DD012381 | LOC115108706[nr] |
| AMEX60DD031758 | LOC115082314[nr]\|LRRC8C[hs] |
| AMEX60DD041367 | AMEX60DD041367 |
| AMEX60DD016145 | LOC115075977[nr]\|B4GALT3[hs] |
| AMEX60DD027477 | ELMO2 |
| AMEX60DD027328 | RBM38 |
| AMEX60DDU001018276 | AMEX60DDU001018276 |
| AMEX60DD048051 | MRPS9[hs] |
| AMEX60DD036983 | ROHU_001488[nr] |
| AMEX60DD029925 | ZC3H10 |
| AMEX60DD025989 | AMEX60DD025989 |
| AMEX60DD016801 | LMNA |
| AMEX60DD023475 | CCDC174 |
| AMEX60DDU001036583 | AMEX60DDU001036583 |
| AMEX60DDU001020312 | AMEX60DDU001020312 |
| AMEX60DDU001041306 | AMEX60DDU001041306 |
| AMEX60DDU001038845 | AMEX60DDU001038845 |
| AMEX60DDU001013847 | L1TD1[nr] |
| AMEX60DD012278 | LOC108699326[nr] |
| AMEX60DD004859 | AMEX60DD004859 |
| AMEX60DDU001036907 | AMEX60DDU001036907 |
| AMEX60DDU001030764 | LOC112545658[nr] |
| AMEX60DD039277 | CBLN2 |
| AMEX60DD054078 | WSB1[nr] |
| AMEX60DDU001004927 | USP45[nr] |
| AMEX60DD049169 | TRPC4 |
| AMEX60DD027271 | LOC115082541[nr]\|CTSZ[hs] |
| AMEX60DD035117 | LAMA4 |
| AMEX60DDU001007549 | AMEX60DDU001007549 |
| AMEX60DD036962 | AMEX60DD036962 |
| AMEX60DDU001020116 | AMEX60DDU001020116 |
| AMEX60DDU001007281 | AMEX60DDU001007281 |
| AMEX60DD051314 | CFAP74 |

| | |
| --- | --- |
| AMEX60DD019215 | AMEX60DD019215 |
| AMEX60DD034576 | AMEX60DD034576 |
| AMEX60DD042689 | AMEX60DD042689 |
| AMEX60DD044245 | NFKB1 |
| AMEX60DD018054 | LOC115475740[nr]\|ZNF574[hs] |
| AMEX60DDU001034276 | AMEX60DDU001034276 |
| AMEX60DDU001010065 | AMEX60DDU001010065 |
| AMEX60DDU001005815 | AMEX60DDU001005815 |
| AMEX60DDU001000814 | AMEX60DDU001000814 |
| AMEX60DDU001040852 | AMEX60DDU001040852 |
| AMEX60DDU001037336 | AMEX60DDU001037336 |
| AMEX60DD028345 | LOC115094188[nr]\|NUFIP2[hs] |
| AMEX60DD018456 | LOC108715740[nr]\|PDE4DIP[hs] |
| AMEX60DDU001013177 | AMEX60DDU001013177 |
| AMEX60DDU001041745 | ROHU_010521[nr] |
| AMEX60DD007300 | AMEX60DD007300 |
| AMEX60DD039681 | LOC113985072[nr]\|SNTG1[hs] |
| AMEX60DD040860 | LOC101950087[nr]\|ZKSCAN8[hs] |
| AMEX60DDU001027055 | AMEX60DDU001027055 |
| AMEX60DDU001020915 | LOC115088534[nr]\|HARBI1[hs] |
| AMEX60DD001187 | AMEX60DD001187 |
| AMEX60DDU001025684 | AMEX60DDU001025684 |
| AMEX60DD012032 | ZFYVE26 |
| AMEX60DD015703 | INSRR.L[nr] |
| AMEX60DD001719 | LSG1 |
| AMEX60DD037462 | AMEX60DD037462 |
| AMEX60DDU001010476 | AMEX60DDU001010476 |
| AMEX60DD055312 | LOC102120379[nr]\|FTCDNL1[hs] |
| AMEX60DD005321 | PSMC3 |
| AMEX60DD013492 | DR999_PMT10693[nr]\|C19ORF25[hs] |
| AMEX60DD000981 | LOC105357518[nr]\|NIPSNAP1[hs] |
| AMEX60DD013173 | AMEX60DD013173 |
| AMEX60DD017114 | GALNS |
| AMEX60DDU001035380 | LOC115101604[nr] |
| AMEX60DD052527 | PTEN |
| AMEX60DD050529 | LLAP_11410[nr]\|SCAI[hs] |
| AMEX60DDU001001024 | ALKBH3.L[nr] |
| AMEX60DDU001041783 | NUAK1 |
| AMEX60DD034281 | AMEX60DD034281 |
| AMEX60DD013277 | AMEX60DD013277 |
| AMEX60DD003378 | TP53BP1 |
| AMEX60DD047783 | WDR3[nr] |
| AMEX60DD002068 | ROHU_007132[nr] |
| AMEX60DD019478 | ROHU_007132[nr] |
| AMEX60DD035884 | ROHU_007132[nr] |

| | |
| --- | --- |
| AMEX60DD032615 | DNMT3A |
| AMEX60DD036613 | PRDM9 |
| AMEX60DD028680 | PPP1R16B |
| AMEX60DDU001027237 | AMEX60DDU001027237 |
| AMEX60DDU001020162 | AMEX60DDU001020162 |
| AMEX60DDU001018891 | AMEX60DDU001018891 |
| AMEX60DDU001004972 | LOC115088534[nr] |
| AMEX60DD050969 | WDR3[nr]\|LOC340211[hs] |
| AMEX60DDU001001864 | DPX16_22896[nr] |
| AMEX60DDU001006735 | AMEX60DDU001006735 |
| AMEX60DD031491 | PCYT2 |
| AMEX60DD018186 | COLGALT2 |
| AMEX60DD011949 | RPAP1 |
| AMEX60DDU001041202 | D9C73_028119[nr] |
| AMEX60DD037061 | NEXMIF |
| AMEX60DDU001011698 | AMEX60DDU001011698 |
| AMEX60DDU001024733 | AMEX60DDU001024733 |
| AMEX60DD051717 | LOC104353675[nr]\|ALOX5[hs] |
| AMEX60DD011118 | PSA3[nr]\|PSMA3[hs] |
| AMEX60DD048362 | AMEX60DD048362 |
| AMEX60DDU001011639 | AMEX60DDU001011639 |
| AMEX60DDU001006908 | AMEX60DDU001006908 |
| AMEX60DDU001019890 | AMEX60DDU001019890 |
| AMEX60DDU001007316 | AMEX60DDU001007316 |
| AMEX60DDU001022276 | AMEX60DDU001022276 |
| AMEX60DDU001027549 | AMEX60DDU001027549 |
| AMEX60DD034456 | SLC8A1 |
| AMEX60DDU001028994 | AMEX60DDU001028994 |
| AMEX60DD027200 | XKR7 |
| AMEX60DD011485 | FBXO34 |
| AMEX60DD008521 | NOP10 |
| AMEX60DDU001027582 | AMEX60DDU001027582 |
| AMEX60DDU001015348 | AMEX60DDU001015348 |
| AMEX60DD034069 | SOBP |
| AMEX60DD008128 | PFKFB3 |
| AMEX60DDU001039241 | AMEX60DDU001039241 |
| AMEX60DD049969 | LOC115459616[nr]\|CCKAR[hs] |
| AMEX60DD017019 | NIP7 |
| AMEX60DD027057 | PRPF6[nr] |
| AMEX60DDU001039969 | AMEX60DDU001039969 |
| AMEX60DD018219 | ZBTB37 |
| AMEX60DDU001000128 | ROHU_010447[nr]\|PPP2CB[hs] |
| AMEX60DD042353 | IQGAP2 |
| AMEX60DD034397 | VTA1 |
| AMEX60DD031929 | RNASEH2A |

| | |
| --- | --- |
| AMEX60DD029917 | LOC113065525[nr]\|MYL6[hs] |
| AMEX60DDU001038688 | AMEX60DDU001038688 |
| AMEX60DDU001008228 | AMEX60DDU001008228 |
| AMEX60DD030129 | NDST1 |
| AMEX60DD053273 | MCMBP |
| AMEX60DD008694 | SRSF3 |
| AMEX60DD049356 | RPL23A |
| AMEX60DDU001006863 | AMEX60DDU001006863 |
| AMEX60DD044303 | AMEX60DD044303 |
| AMEX60DD044305 | AMEX60DD044305 |
| AMEX60DD040688 | DR999_PMT16206[nr]\|CYLD[hs] |
| AMEX60DD029083 | POLDIP3 |
| AMEX60DD028775 | AMEX60DD028775 |
| AMEX60DDU001001645 | LOC114654401[nr] |
| AMEX60DDU001036776 | AMEX60DDU001036776 |
| AMEX60DDU001005899 | AMEX60DDU001005899 |
| AMEX60DDU001006001 | AMEX60DDU001006001 |
| AMEX60DD040128 | DR999_PMT11983[nr]\|FAT1[hs] |
| AMEX60DD001434 | LRRTM4 |
| AMEX60DD021121 | PORCN |
| AMEX60DD056105 | AMEX60DD056105 |
| AMEX60DD022152 | OLAH |
| AMEX60DDU001025707 | AMEX60DDU001025707 |
| AMEX60DD036126 | TGFB2 |
| AMEX60DD014377 | UNC13A |
| AMEX60DD005084 | NAT10 |
| AMEX60DDU001005041 | RTL1[hs] |
| AMEX60DD052887 | LOC114595149[nr] |
| AMEX60DD018982 | PIGK |
| AMEX60DDU001008509 | AMEX60DDU001008509 |
| AMEX60DDU001042010 | AMEX60DDU001042010 |
| AMEX60DD013697 | SHC2 |
| AMEX60DD006627 | AMEX60DD006627 |
| AMEX60DD025389 | LOC112842973[nr] |
| AMEX60DDU001026368 | AMEX60DDU001026368 |
| AMEX60DD035847 | N321_11115[nr]\|FBXO48[hs] |
| AMEX60DDU001016127 | LOC114440617[nr]\|ENV[hs] |
| AMEX60DDU001003157 | AMEX60DDU001003157 |
| AMEX60DD030845 | MRPL38 |
| AMEX60DD053907 | AMEX60DD053907 |
| AMEX60DD056538 | LOC113615200[nr]\|ZNF551[hs] |
| AMEX60DD050766 | AMEX60DD050766 |
| AMEX60DDU001037315 | LOC113659976[nr] |
| AMEX60DDU001033097 | D9C73_028350[nr]\|LOC340211[hs] |
| AMEX60DD009280 | RIPK3 |

| | |
|---|---|
| AMEX60DD004619 | TMEM216 |
| AMEX60DD006070 | LOC104694771[nr]|MTMR9[hs] |
| AMEX60DDU001012671 | LOC114427641[nr] |
| AMEX60DDU001039086 | PEG10[nr]|HCG_1642748[hs] |
| AMEX60DD035030 | FMN2 |
| AMEX60DD039600 | AMEX60DD039600 |
| AMEX60DD001956 | HLTF |
| AMEX60DD049148 | AMEX60DD049148 |
| AMEX60DD051686 | AMEX60DD051686 |
| AMEX60DDU001019830 | LOC102351696[nr] |
| AMEX60DDU001037752 | AMEX60DDU001037752 |
| AMEX60DDU001029909 | AMEX60DDU001029909 |
| AMEX60DDU001029706 | AMEX60DDU001029706 |
| AMEX60DDU001013384 | AMEX60DDU001013384 |
| AMEX60DD007487 | LOC105612842[nr]|MUC19[hs] |
| AMEX60DD032708 | SCARA3 |
| AMEX60DDU001036188 | AMEX60DDU001036188 |
| AMEX60DD023190 | PHYPO_G00101630[nr]|RYBP[hs] |
| AMEX60DDU001023959 | AMEX60DDU001023959 |
| AMEX60DD030953 | RAB37 |
| AMEX60DDU001012763 | AMEX60DDU001012763 |
| AMEX60DD023219 | MTMR14 |
| AMEX60DDU001005273 | AMEX60DDU001005273 |
| AMEX60DD046272 | LOC111947684[nr] |
| AMEX60DD030163 | RNF130 |
| AMEX60DD053899 | LOC109979725[nr]|ENV[hs] |
| AMEX60DD030164 | TBC1D9B |
| AMEX60DD048580 | MID1 |
| AMEX60DD028985 | XELAEV_18017151MG[nr] |
| AMEX60DD043986 | YTHDC1 |
| AMEX60DD028616 | LOC108698892[nr]|ERV3-2[hs] |
| AMEX60DD055770 | LOC108698892[nr]|ERV3-2[hs] |
| AMEX60DD028146 | AB205_0022900[nr]|ZNF300[hs] |
| AMEX60DD028484 | AMEX60DD028484 |
| AMEX60DDU001036951 | LOC115106004[nr] |
| AMEX60DD041846 | GOLPH3 |
| AMEX60DD012226 | PPP2R3C |
| AMEX60DD012956 | PHF23 |
| AMEX60DDU001009627 | AMEX60DDU001009627 |
| AMEX60DD016688 | C19ORF12 |
| AMEX60DD019823 | MAST2 |
| AMEX60DDU001017312 | AMEX60DDU001017312 |
| AMEX60DD044535 | CASP6 |
| AMEX60DDU001013389 | AMEX60DDU001013389 |
| AMEX60DD054979 | ALS2 |

| | |
|---|---|
| AMEX60DD019712 | CYP4B1[hs] |
| AMEX60DD008319 | LOC104147917[nr]\|SLC16A7[hs] |
| AMEX60DD024779 | LOC112113148[nr]\|LGALS4[hs] |
| AMEX60DD050701 | DIPK1B |
| AMEX60DDU001005975 | AMEX60DDU001005975 |
| AMEX60DDU001024841 | AMEX60DDU001024841 |
| AMEX60DD052989 | ORF2[nr] |
| AMEX60DDU001022019 | LOC104406268[nr]\|SYN2[hs] |
| AMEX60DD004123 | EZH2 |
| AMEX60DDU001039885 | AMEX60DDU001039885 |
| AMEX60DD007727 | KITLG[hs] |
| AMEX60DDU001006757 | AMEX60DDU001006757 |
| AMEX60DD023909 | TMF1 |
| AMEX60DDU001007111 | AMEX60DDU001007111 |
| AMEX60DD049688 | AMEX60DD049688 |
| AMEX60DD027001 | EEF1A2 |
| AMEX60DDU001039395 | LOC109072652[nr]\|NAG13[hs] |
| AMEX60DD054238 | BCL7B |
| AMEX60DDU001028973 | AMEX60DDU001028973 |
| AMEX60DD004831 | PARVA |
| AMEX60DD024981 | LOC115479482[nr]\|RBM4B[hs] |
| AMEX60DD011266 | PARPI_0015972[nr]\|CPSF2[hs] |
| AMEX60DDU001021596 | VMD2[nr] |
| AMEX60DD055835 | GSONMT00003642001[nr] |
| AMEX60DD034786 | AMEX60DD034786 |
| AMEX60DD050078 | AMEX60DD050078 |
| AMEX60DD046656 | SEMA4F |
| AMEX60DDU001002628 | AMEX60DDU001002628 |
| AMEX60DD046478 | ASZ78_015151[nr]\|RHOBTB2[hs] |
| AMEX60DD004687 | LOC107688180[nr]\|KCNC1[hs] |
| AMEX60DD017197 | AMEX60DD017197 |
| AMEX60DD037271 | LOC108698892[nr]\|NYNRIN[hs] |
| AMEX60DDU001022169 | LOC114595149[nr] |
| AMEX60DD003156 | AMEX60DD003156 |
| AMEX60DDU001021551 | LOC115134013[nr] |
| AMEX60DD016338 | LOC108697800[nr] |
| AMEX60DDU001011712 | AMEX60DDU001011712 |
| AMEX60DD043073 | AMEX60DD043073 |
| AMEX60DD049484 | DCUN1D5 |
| AMEX60DDU001018326 | AMEX60DDU001018326 |
| AMEX60DD040975 | ZNF84 |
| AMEX60DDU001036010 | AMEX60DDU001036010 |
| AMEX60DD025679 | AP5Z1 |
| AMEX60DD032561 | SNX17 |
| AMEX60DDU001003856 | LOC106098505[nr] |

| | |
|---|---|
| AMEX60DD041668 | SETBP1 |
| AMEX60DD026748 | LOC108696041[nr]\|MFAP5[hs] |
| AMEX60DD049815 | SPCS2 |
| AMEX60DD039852 | AMEX60DD039852 |
| AMEX60DD023391 | MCM2 |
| AMEX60DD035476 | XRN2 |
| AMEX60DD027378 | AMEX60DD027378 |
| AMEX60DDU001020786 | AMEX60DDU001020786 |
| AMEX60DDU001007998 | AMEX60DDU001007998 |
| AMEX60DD004868 | SYT9 |
| AMEX60DD002887 | POLB[nr] |
| AMEX60DD004801 | AMPD3 |
| AMEX60DD003511 | SYNM |
| AMEX60DDU001015725 | AMEX60DDU001015725 |
| AMEX60DDU001034631 | AMEX60DDU001034631 |
| AMEX60DD028448 | TOX2 |
| AMEX60DD005939 | CUNH1ORF216[nr]\|C1ORF216[hs] |
| AMEX60DD002673 | MRPL44 |
| AMEX60DD052308 | AMEX60DD052308 |
| AMEX60DD026987 | CHRNA4 |
| AMEX60DD031067 | RHOT1 |
| AMEX60DDU001023399 | UY3_18195[nr] |
| AMEX60DDU001032081 | LOC101944505[nr] |
| AMEX60DD034393 | ADGRG6[nr] |
| AMEX60DDU001041602 | AMEX60DDU001041602 |
| AMEX60DDU001017773 | AMEX60DDU001017773 |
| AMEX60DD056434 | ZNF436[nr]\|ZNF79[hs] |
| AMEX60DDU001008943 | AMEX60DDU001008943 |
| AMEX60DD055003 | CARF |
| AMEX60DD043598 | LOC112117294[nr]\|ZNF718[hs] |
| AMEX60DD021786 | AMEX60DD021786 |
| AMEX60DDU001011675 | AMEX60DDU001011675 |
| AMEX60DD007758 | ANKS1B |
| AMEX60DD041709 | AMEX60DD041709 |
| AMEX60DD049248 | RXFP2[hs] |
| AMEX60DD028793 | PRELID2 |
| AMEX60DD037854 | AMEX60DD037854 |
| AMEX60DD043319 | AMEX60DD043319 |
| AMEX60DD007318 | CORO1B |
| AMEX60DD017563 | LOC103345346[nr] |
| AMEX60DD000412 | CRKL |
| AMEX60DDU001021669 | AMEX60DDU001021669 |
| AMEX60DD024782 | LOC115480960[nr] |
| AMEX60DDU001006046 | LOC115384260[nr] |
| AMEX60DD003436 | LOC115460690[nr] |

| | |
|---|---|
| AMEX60DDU001002359 | AMEX60DDU001002359 |
| AMEX60DD007414 | AASS[nr] |
| AMEX60DD029700 | NACA |
| AMEX60DDU001016681 | TAFII70[nr] |
| AMEX60DD029762 | ARHGAP9 |
| AMEX60DD053145 | ZDHHC6 |
| AMEX60DD008377 | NT5DC3 |
| AMEX60DD025349 | AMEX60DD025349 |
| AMEX60DDU001002667 | LOC110565982[nr]\|USP13[hs] |
| AMEX60DD022825 | AMEX60DD022825 |
| AMEX60DD005875 | ASZ78_001691[nr]\|TXNDC16[hs] |
| AMEX60DD005195 | TSPAN18 |
| AMEX60DD027879 | RGS14 |
| AMEX60DD034097 | BVES |
| AMEX60DD013067 | AMEX60DD013067 |
| AMEX60DD018514 | AMEX60DD018514 |
| AMEX60DDU001011010 | LOC109047765[nr] |
| AMEX60DD046778 | AGPAT3 |
| AMEX60DD046112 | AMEX60DD046112 |
| AMEX60DD036643 | AMEX60DD036643 |
| AMEX60DDU001023184 | AMEX60DDU001023184 |
| AMEX60DD015541 | FCSK |
| AMEX60DD011023 | AMEX60DD011023 |
| AMEX60DD030835 | EXOC7 |
| AMEX60DD026057 | SCAP |
| AMEX60DD021567 | GALNT11 |
| AMEX60DDU001000136 | AMEX60DDU001000136 |
| AMEX60DD001401 | AAK1 |
| AMEX60DD004845 | FAR1 |
| AMEX60DD054239 | TBL2 |
| AMEX60DD017841 | OGFOD1[nr] |
| AMEX60DDU001001219 | AMEX60DDU001001219 |
| AMEX60DDU001037206 | AMEX60DDU001037206 |
| AMEX60DDU001032547 | AMEX60DDU001032547 |
| AMEX60DD045588 | ATP10D[nr]\|ATP10B[hs] |
| AMEX60DDU001028634 | ARMT1[nr] |
| AMEX60DDU001012361 | AMEX60DDU001012361 |
| AMEX60DD019135 | AMEX60DD019135 |
| AMEX60DD045536 | KDR |
| AMEX60DDU001017711 | AMEX60DDU001017711 |
| AMEX60DD037154 | LOC101931195[nr]\|PICALM[hs] |
| AMEX60DD007614 | AMEX60DD007614 |
| AMEX60DDU001025262 | AMEX60DDU001025262 |
| AMEX60DD034390 | HIVEP2 |
| AMEX60DDU001021933 | AMEX60DDU001021933 |

| | |
|---|---|
| AMEX60DD040507 | LOC102942809[nr]\|ASAP1[hs] |
| AMEX60DD039787 | RAB2A |
| AMEX60DD041729 | DYM |
| AMEX60DDU001038624 | LOC114552212[nr] |
| AMEX60DD040401 | COL14A1 |
| AMEX60DD031160 | AXIN2 |
| AMEX60DDU001003020 | AMEX60DDU001003020 |
| AMEX60DDU001022762 | AMEX60DDU001022762 |
| AMEX60DDU001018182 | COL6A6.L[nr] |
| AMEX60DD000627 | WDR66 |
| AMEX60DD008365 | SLC41A2 |
| AMEX60DDU001007444 | AMEX60DDU001007444 |
| AMEX60DD007448 | RINT1[nr] |
| AMEX60DD027736 | PCYOX1L |
| AMEX60DD040979 | AMEX60DD040979 |
| AMEX60DDU001037564 | AMEX60DDU001037564 |
| AMEX60DD012387 | AMEX60DD012387 |
| AMEX60DD013469 | SLC39A3 |
| AMEX60DD041952 | DAB2 |
| AMEX60DD017146 | LOC113409628[nr]\|ZNF469[hs] |
| AMEX60DDU001010627 | AMEX60DDU001010627 |
| AMEX60DD043796 | RNF170 |
| AMEX60DDU001002200 | AMEX60DDU001002200 |
| AMEX60DD045002 | LOC106732794[nr] |
| AMEX60DD025623 | LOC115095782[nr]\|RAB7A[hs] |
| AMEX60DDU001003241 | AMEX60DDU001003241 |
| AMEX60DD055692 | LOC115088534[nr]\|HARBI1[hs] |
| AMEX60DD006398 | PMPCB |
| AMEX60DDU001028714 | AMEX60DDU001028714 |
| AMEX60DD035896 | FOXN2 |
| AMEX60DD052453 | LOC106702273[nr] |
| AMEX60DD001895 | MBNL1 |
| AMEX60DDU001012564 | AMEX60DDU001012564 |
| AMEX60DD038926 | LOC115084727[nr]\|MUC4[hs] |
| AMEX60DD011036 | GPR132 |
| AMEX60DD027080 | ZGPAT |
| AMEX60DDU001013038 | AMEX60DDU001013038 |
| AMEX60DD001339 | AMEX60DD001339 |
| AMEX60DD029124 | AMEX60DD029124 |
| AMEX60DD043460 | SNAPC3 |
| AMEX60DDU001033564 | GSONMT00047382001[nr] |
| AMEX60DDU001013284 | PARPI_0033688[nr] |
| AMEX60DDU001021344 | DR999_PMT08679[nr]\|KCNT1[hs] |
| AMEX60DDU001038473 | AMEX60DDU001038473 |
| AMEX60DDU001018145 | AMEX60DDU001018145 |

| | |
|---|---|
| AMEX60DDU001031714 | AMEX60DDU001031714 |
| AMEX60DD006542 | VWF |
| AMEX60DD011300 | AMEX60DD011300 |
| AMEX60DDU001012203 | AMEX60DDU001012203 |
| AMEX60DD025816 | AMEX60DD025816 |
| AMEX60DD046534 | LOC114668437[nr] |
| AMEX60DD056164 | AMEX60DD056164 |
| AMEX60DDU001026057 | LPAR1 |
| AMEX60DD036158 | AMEX60DD036158 |
| AMEX60DD044329 | PRSS12 |
| AMEX60DD049532 | MAML2[nr]\|MLL-MAML2[hs] |
| AMEX60DD055466 | SLC30A6 |
| AMEX60DD055009 | WDR3[nr]\|LOC340211[hs] |
| AMEX60DDU001026907 | AMEX60DDU001026907 |
| AMEX60DDU001034316 | CAMSAP3 |
| AMEX60DDU001030206 | AMEX60DDU001030206 |
| AMEX60DD041376 | LOC115079650[nr]\|APH1A[hs] |
| AMEX60DDU001021632 | AMEX60DDU001021632 |
| AMEX60DD037665 | APLN[nr] |
| AMEX60DD037093 | PGK[nr] |
| AMEX60DD014902 | PIP5K1A |
| AMEX60DDU001025983 | AMEX60DDU001025983 |
| AMEX60DD028624 | DHX35 |
| AMEX60DD039683 | AMEX60DD039683 |
| AMEX60DDU001029659 | AMEX60DDU001029659 |
| AMEX60DD027451 | AMEX60DD027451 |
| AMEX60DD010264 | LASP1 |
| AMEX60DD000288 | TREES_T100009970[nr] |
| AMEX60DD056574 | AMEX60DD056574 |
| AMEX60DDU001029469 | AMEX60DDU001029469 |
| AMEX60DD006771 | BHLHE41 |
| AMEX60DD038313 | RIOK1 |
| AMEX60DD025798 | LOC111606787[nr] |
| AMEX60DD020480 | IBA57[nr] |
| AMEX60DDU001007772 | AMEX60DDU001007772 |
| AMEX60DD052837 | LOC115459263[nr]\|PI4K2A[hs] |
| AMEX60DD024126 | AMEX60DD024126 |
| AMEX60DDU001042059 | AMEX60DDU001042059 |
| AMEX60DDU001025160 | AMEX60DDU001025160 |
| AMEX60DD003892 | INSYN1 |
| AMEX60DDU001025568 | AMEX60DDU001025568 |
| AMEX60DDU001027003 | AMEX60DDU001027003 |
| AMEX60DD003554 | AMEX60DD003554 |
| AMEX60DD042011 | FD755_018698[nr]\|PAIP1[hs] |
| AMEX60DDU001007351 | XELAEV_18035274MG[nr]\|POL[hs] |

| | |
|---|---|
| AMEX60DD055069 | METTL21A |
| AMEX60DD010914 | LOC115466179[nr]\|TAP1[hs] |
| AMEX60DD031909 | WDR83 |
| AMEX60DDU001017377 | DPX16_21124[nr] |
| AMEX60DD049566 | LOC115091952[nr]\|PANX1[hs] |
| AMEX60DD006282 | AMEX60DD006282 |
| AMEX60DDU001005485 | ROHU_010342[nr] |
| AMEX60DDU001006673 | THG1L |
| AMEX60DDU001025059 | AMEX60DDU001025059 |
| AMEX60DDU001027746 | IP6K3[nr] |
| AMEX60DD014262 | AMEX60DD014262 |
| AMEX60DD033939 | AMEX60DD033939 |
| AMEX60DD051721 | ALOX5 |
| AMEX60DDU001038570 | AMEX60DDU001038570 |
| AMEX60DD036739 | AMEX60DD036739 |
| AMEX60DD011302 | STON2 |
| AMEX60DDU001009042 | AMEX60DDU001009042 |
| AMEX60DD011164 | AMEX60DD011164 |
| AMEX60DDU001005017 | LOC114020673[nr]\|NUP85[hs] |
| AMEX60DDU001034277 | AMEX60DDU001034277 |
| AMEX60DDU001001169 | AMEX60DDU001001169 |
| AMEX60DD025878 | OCM4.5[nr]\|OCM[hs] |
| AMEX60DDU001026978 | AMEX60DDU001026978 |
| AMEX60DDU001031507 | AMEX60DDU001031507 |
| AMEX60DD035618 | AFTPH |
| AMEX60DD043889 | PTPN13 |
| AMEX60DD028369 | ALDOA[hs] |
| AMEX60DDU001010176 | AMEX60DDU001010176 |
| AMEX60DD046322 | LOC115468296[nr]\|TRIM39[hs] |
| AMEX60DD000474 | SFI1 |
| AMEX60DDU001003701 | AMEX60DDU001003701 |
| AMEX60DDU001030739 | AMEX60DDU001030739 |
| AMEX60DD056436 | AMEX60DD056436 |
| AMEX60DD032186 | LOC111948367[nr] |
| AMEX60DD056355 | LOC108799640[nr]\|TUBA1A[hs] |
| AMEX60DD025948 | DRG2 |
| AMEX60DD039639 | RTL1[hs] |
| AMEX60DDU001012405 | AMEX60DDU001012405 |
| AMEX60DDU001027765 | AMEX60DDU001027765 |
| AMEX60DDU001041870 | AMEX60DDU001041870 |
| AMEX60DDU001009634 | AMEX60DDU001009634 |
| AMEX60DD014838 | PKLR |
| AMEX60DDU001012649 | SMIM28 |
| AMEX60DD011997 | CRIP1 |
| AMEX60DDU001003322 | AMEX60DDU001003322 |

| | |
|---|---|
| AMEX60DD043722 | PARPI_0007636[nr]|SEPTIN11[hs] |
| AMEX60DDU001018859 | UY3_09865[nr] |
| AMEX60DD007118 | AMEX60DD007118 |
| AMEX60DD029550 | AMEX60DD029550 |
| AMEX60DD002398 | AMEX60DD002398 |
| AMEX60DD039517 | TTC39C |
| AMEX60DDU001014303 | LOC114595149[nr] |
| AMEX60DDU001040505 | LOC106702273[nr]|ENV[hs] |
| AMEX60DDU001040927 | LOC114595149[nr]|LOC100130764[hs] |
| AMEX60DDU001000223 | AMEX60DDU001000223 |
| AMEX60DD045923 | AMEX60DD045923 |
| AMEX60DD024965 | LOC115097488[nr]|SLC22A6[hs] |
| AMEX60DDU001032538 | AMEX60DDU001032538 |
| AMEX60DD009917 | AMEX60DD009917 |
| AMEX60DD027549 | SLC9A8 |
| AMEX60DD035337 | AMEX60DD035337 |
| AMEX60DDU001008070 | AMEX60DDU001008070 |
| AMEX60DD053986 | NXPE4[hs] |
| AMEX60DD003985 | MPI |
| AMEX60DD032459 | LOC114595135[nr]|ZNF84[hs] |
| AMEX60DDU001002917 | LOC106537159[nr] |
| AMEX60DD053475 | AMEX60DD053475 |
| AMEX60DDU001003310 | AMEX60DDU001003310 |
| AMEX60DDU001018832 | LOC103306367[nr] |
| AMEX60DD032650 | AMEX60DD032650 |
| AMEX60DDU001005252 | LLAP_21020[nr]|EED[hs] |
| AMEX60DD006374 | ZCRB1 |
| AMEX60DD000642 | ORAI1 |
| AMEX60DD035051 | H920_15315[nr]|SRSF7[hs] |
| AMEX60DD050427 | NTNG2[nr] |
| AMEX60DD002672 | AMEX60DD002672 |
| AMEX60DDU001007592 | AMEX60DDU001007592 |
| AMEX60DD030505 | CHADL[nr] |
| AMEX60DD012898 | AMEX60DD012898 |
| AMEX60DD013916 | AMEX60DD013916 |
| AMEX60DD014552 | AMEX60DD014552 |
| AMEX60DD024918 | LOC109072652[nr] |
| AMEX60DD014083 | MAST3 |
| AMEX60DD027926 | LOC115073449[nr] |
| AMEX60DD033889 | KLHL32 |
| AMEX60DD011222 | LOC111946802[nr] |
| AMEX60DDU001024008 | AMEX60DDU001024008 |
| AMEX60DD036888 | GDPD2 |
| AMEX60DDU001040052 | AMEX60DDU001040052 |
| AMEX60DD028790 | LARS1 |

| | |
| --- | --- |
| AMEX60DDU001010014 | AMEX60DDU001010014 |
| AMEX60DD002746 | SPSB4 |
| AMEX60DDU001019450 | AMEX60DDU001019450 |
| AMEX60DD028165 | AB205_0155200[nr] |
| AMEX60DD037969 | AMEX60DD037969 |
| AMEX60DDU001013037 | AMEX60DDU001013037 |
| AMEX60DD032898 | RHAG[hs] |
| AMEX60DD039082 | KCNG2[nr] |
| AMEX60DD038208 | RAB31 |
| AMEX60DDU001016086 | AMEX60DDU001016086 |
| AMEX60DDU001037405 | AMEX60DDU001037405 |
| AMEX60DD020525 | LOC115087855[nr]\|CYB5R4[hs] |
| AMEX60DD052097 | N/A |
| AMEX60DD004173 | MFGE8[nr]\|EDIL3[hs] |
| AMEX60DDU001021694 | AMEX60DDU001021694 |
| AMEX60DD022334 | LOC103922364[nr]\|LOC285929[hs] |
| AMEX60DDU001012860 | AMEX60DDU001012860 |
| AMEX60DD036129 | FD754_019020[nr]\|LYPLAL1[hs] |
| AMEX60DD009791 | AMEX60DD009791 |
| AMEX60DDU001040575 | LOC115088534[nr]\|HARBI1[hs] |
| AMEX60DDU001003705 | AMEX60DDU001003705 |
| AMEX60DD024587 | AMEX60DD024587 |
| AMEX60DD040248 | FZD6 |
| AMEX60DDU001016407 | AMEX60DDU001016407 |
| AMEX60DD040706 | LRRC24 |
| AMEX60DD004714 | AMEX60DD004714 |
| AMEX60DD003468 | RGMA |
| AMEX60DDU001005698 | AMEX60DDU001005698 |
| AMEX60DDU001009424 | AMEX60DDU001009424 |
| AMEX60DD027137 | PSMF1 |
| AMEX60DD049171 | TRPC4 |
| AMEX60DDU001023910 | LOC115093239[nr] |
| AMEX60DD009193 | LOC115074107[nr]\|TREM2[hs] |
| AMEX60DD034258 | CTGF[nr]\|CCN2[hs] |
| AMEX60DD044614 | LOC109975224[nr]\|RTL1[hs] |
| AMEX60DDU001025790 | AMEX60DDU001025790 |
| AMEX60DD019552 | TCEANC2 |
| AMEX60DDU001003271 | LOC106705246[nr] |
| AMEX60DD005230 | AMEX60DD005230 |
| AMEX60DD035166 | TMEM181[nr]\|HCG18157[hs] |
| AMEX60DDU001016545 | AMEX60DDU001016545 |
| AMEX60DD048364 | LOC115077003[nr] |
| AMEX60DDU001036340 | AMEX60DDU001036340 |
| AMEX60DD038289 | LYRM4 |
| AMEX60DDU001034118 | AMEX60DDU001034118 |

| | |
| --- | --- |
| AMEX60DDU001013709 | AMEX60DDU001013709 |
| AMEX60DD041808 | COX1 |
| AMEX60DD002763 | SLC39A14 |
| AMEX60DDU001008593 | AMEX60DDU001008593 |
| AMEX60DD024773 | AMEX60DD024773 |
| AMEX60DDU001015437 | AMEX60DDU001015437 |
| AMEX60DD052570 | E1301_TTI023775[nr] |
| AMEX60DD053132 | AMEX60DD053132 |
| AMEX60DDU001020516 | DUI87_00025[nr] |
| AMEX60DD026103 | LOC115083935[nr]\|ZBED6[hs] |
| AMEX60DD010814 | VPS52 |
| AMEX60DDU001013362 | AMEX60DDU001013362 |
| AMEX60DD055380 | ACADL |
| AMEX60DDU001011650 | AMEX60DDU001011650 |
| AMEX60DD018957 | DNAJB4 |
| AMEX60DD048436 | LOC115078221[nr]\|VWA5A[hs] |
| AMEX60DD049316 | WDR3[nr] |
| AMEX60DD035444 | CFAP36 |
| AMEX60DDU001017749 | LOC113406115[nr] |
| AMEX60DD010422 | AMEX60DD010422 |
| AMEX60DD012637 | AMEX60DD012637 |
| AMEX60DD032317 | LOC104287732[nr]\|ZNF268[hs] |
| AMEX60DD006154 | NT5C1A |
| AMEX60DDU001004519 | AMEX60DDU001004519 |
| AMEX60DD019952 | AKR1A1 |
| AMEX60DDU001028989 | AMEX60DDU001028989 |
| AMEX60DDU001021787 | LOC108264069[nr] |
| AMEX60DD046844 | AMEX60DD046844 |
| AMEX60DD013228 | SNAPC2 |
| AMEX60DD019193 | AB205_0190270[nr]\|SLC25A23[hs] |
| AMEX60DD015862 | IGLON5[nr] |
| AMEX60DDU001007090 | AMEX60DDU001007090 |
| AMEX60DD027243 | PHACTR3 |
| AMEX60DDU001008334 | AMEX60DDU001008334 |
| AMEX60DDU001005612 | AMEX60DDU001005612 |
| AMEX60DDU001040061 | AMEX60DDU001040061 |
| AMEX60DDU001035987 | AMEX60DDU001035987 |
| AMEX60DD025326 | LOC114595149[nr] |
| AMEX60DD054075 | KSR1 |
| AMEX60DDU001009658 | AMEX60DDU001009658 |
| AMEX60DD053960 | LOC108797113[nr] |
| AMEX60DD052961 | MFSD13A |
| AMEX60DDU001017818 | AMEX60DDU001017818 |
| AMEX60DD056087 | MYLK |
| AMEX60DDU001008437 | LOC114772546[nr] |

| | |
|---|---|
| AMEX60DD005119 | DPX16_5145[nr]\|KIAA1586[hs] |
| AMEX60DD000947 | AMEX60DD000947 |
| AMEX60DDU001023114 | N/A |
| AMEX60DD004827 | LOC101946730[nr]\|MICAL2[hs] |
| AMEX60DD002140 | AGFG1 |
| AMEX60DDU001003561 | AMEX60DDU001003561 |
| AMEX60DD022821 | WIPF3[nr] |
| AMEX60DDU001026080 | AMEX60DDU001026080 |
| AMEX60DDU001040438 | AMEX60DDU001040438 |
| AMEX60DD027704 | ROHU_037325[nr] |
| AMEX60DDU001018727 | AMEX60DDU001018727 |
| AMEX60DDU001037334 | LOC107382430[nr] |
| AMEX60DD000867 | AMEX60DD000867 |
| AMEX60DD012036 | EIF2S1 |
| AMEX60DD012881 | ZBTB4 |
| AMEX60DD045224 | MSMO1.L[nr]\|MSMO1[hs] |
| AMEX60DD054525 | TMEM97 |
| AMEX60DD014770 | AMEX60DD014770 |
| AMEX60DD026242 | FANCA |
| AMEX60DD023027 | GM13212[nr] |
| AMEX60DD007033 | FAM180A |
| AMEX60DDU001015197 | AMEX60DDU001015197 |
| AMEX60DD044225 | AMEX60DD044225 |
| AMEX60DDU001022524 | AMEX60DDU001022524 |
| AMEX60DD035040 | CDC42EP3 |
| AMEX60DDU001032977 | AMEX60DDU001032977 |
| AMEX60DD054393 | AMEX60DD054393 |
| AMEX60DD017619 | GPATCH1 |
| AMEX60DD045859 | HS3ST1 |
| AMEX60DD008986 | LOC115073820[nr] |
| AMEX60DDU001021517 | GSONMT00006483001[nr]\|LOC100130764[hs] |
| AMEX60DD019745 | EFCAB14 |
| AMEX60DD015040 | AMEX60DD015040 |
| AMEX60DD039705 | LOC108695308[nr]\|NPBWR1[hs] |
| AMEX60DDU001002000 | AMEX60DDU001002000 |
| AMEX60DDU001023194 | AMEX60DDU001023194 |
| AMEX60DDU001036506 | AMEX60DDU001036506 |
| AMEX60DDU001007205 | LOC102461666[nr] |
| AMEX60DD013784 | LOC102570101[nr]\|TLE2[hs] |
| AMEX60DDU001039045 | AMEX60DDU001039045 |
| AMEX60DDU001010869 | RIMS3 |
| AMEX60DD025736 | AMEX60DD025736 |
| AMEX60DD049753 | AMEX60DD049753 |
| AMEX60DDU001035583 | GAB3 |
| AMEX60DD032260 | LOC115094715[nr]\|ZNF419[hs] |

| | |
|---|---|
| AMEX60DD037231 | LOC107983103[nr] |
| AMEX60DD016262 | AMEX60DD016262 |
| AMEX60DDU001019096 | DUI87_11674[nr] |
| AMEX60DDU001039367 | AMEX60DDU001039367 |
| AMEX60DD017173 | SLC7A5 |
| AMEX60DD011944 | MAPKBP1 |
| AMEX60DD026333 | LOC106581627[nr] |
| AMEX60DDU001002859 | AMEX60DDU001002859 |
| AMEX60DDU001002685 | AMEX60DDU001002685 |
| AMEX60DD006925 | CACNA1C |
| AMEX60DD040530 | DR999_PMT11221[nr]\|KCNQ3[hs] |
| AMEX60DD017408 | LOC108794945[nr]\|BCAT1[hs] |
| AMEX60DD013006 | AMEX60DD013006 |
| AMEX60DDU001029456 | AMEX60DDU001029456 |
| AMEX60DD047504 | PARPI_0011174[nr]\|GBE1[hs] |
| AMEX60DD003166 | AMEX60DD003166 |
| AMEX60DD022414 | AMEX60DD022414 |
| AMEX60DD016046 | AMEX60DD016046 |
| AMEX60DD056475 | LOC108784482[nr]\|MYH2[hs] |
| AMEX60DD031480 | DV515_00013914[nr]\|ARHGDIA[hs] |
| AMEX60DD016160 | AMEX60DD016160 |
| AMEX60DD054236 | DR999_PMT18719[nr]\|BAZ1B[hs] |
| AMEX60DD013910 | PLVAP |
| AMEX60DD041685 | HAUS1 |
| AMEX60DDU001019660 | LOC109197015[nr] |
| AMEX60DDU001007051 | LOC107983669[nr] |
| AMEX60DD051407 | AMEX60DD051407 |
| AMEX60DD009235 | STRIP1 |
| AMEX60DDU001017180 | AMEX60DDU001017180 |
| AMEX60DD005169 | LOC108698892[nr]\|NYNRIN[hs] |
| AMEX60DDU001034812 | AMEX60DDU001034812 |
| AMEX60DD056240 | TNS1 |
| AMEX60DD036182 | CAPN2 |
| AMEX60DDU001020706 | EDIL3 |
| AMEX60DD025969 | AMEX60DD025969 |
| AMEX60DD012270 | LOC108803380[nr]\|ZNF436[hs] |
| AMEX60DDU001023996 | AMEX60DDU001023996 |
| AMEX60DD029025 | CLK4 |
| AMEX60DDU001027196 | AMEX60DDU001027196 |
| AMEX60DD049547 | ENDOD1 |
| AMEX60DD053917 | LLAP_19204[nr]\|BACE1[hs] |
| AMEX60DD008399 | AMEX60DD008399 |
| AMEX60DD013969 | AMEX60DD013969 |
| AMEX60DD010030 | ATP6V0A1 |
| AMEX60DDU001030300 | XELAEV_18003247MG[nr] |

| | |
| --- | --- |
| AMEX60DD018207 | RABGAP1L |
| AMEX60DD046562 | LOC100619372[nr]\|ZFP2[hs] |
| AMEX60DDU001039037 | AMEX60DDU001039037 |
| AMEX60DD022839 | NSDHL |
| AMEX60DDU001033274 | AMEX60DDU001033274 |
| AMEX60DD029301 | AMEX60DD029301 |
| AMEX60DDU001037886 | LOC111946838[nr] |
| AMEX60DD012205 | AKAP6 |
| AMEX60DD040943 | LOC102462795[nr] |
| AMEX60DDU001001269 | AMEX60DDU001001269 |
| AMEX60DDU001024924 | AMEX60DDU001024924 |
| AMEX60DDU001029800 | AMEX60DDU001029800 |
| AMEX60DDU001020496 | AMEX60DDU001020496 |
| AMEX60DD040404 | MTBP |
| AMEX60DD001475 | N338_02708[nr] |
| AMEX60DD051647 | EIF4EBP2 |
| AMEX60DD030443 | AMEX60DD030443 |
| AMEX60DDU001007187 | AMEX60DDU001007187 |
| AMEX60DDU001027589 | AMEX60DDU001027589 |
| AMEX60DD051839 | AMEX60DD051839 |
| AMEX60DD018275 | AMEX60DD018275 |
| AMEX60DDU001001260 | L1-RT[nr] |
| AMEX60DD017428 | PARPI_0027981[nr]\|PRPF31[hs] |
| AMEX60DDU001038822 | AMEX60DDU001038822 |
| AMEX60DDU001004077 | AMEX60DDU001004077 |
| AMEX60DD016927 | KCNJ9 |
| AMEX60DDU001014973 | AMEX60DDU001014973 |
| AMEX60DD013950 | RFXANK |
| AMEX60DD043068 | CTSL |
| AMEX60DD008303 | PPM1H |
| AMEX60DD021814 | LOC115460730[nr] |
| AMEX60DD045545 | CHIC2 |
| AMEX60DD020759 | CHTF18[hs] |
| AMEX60DDU001037707 | AMEX60DDU001037707 |
| AMEX60DDU001029661 | DPX16_23792[nr]\|ENV[hs] |
| AMEX60DD025706 | AMEX60DD025706 |
| AMEX60DD039212 | E1301_TTI003913[nr] |
| AMEX60DD014018 | DR999_PMT10719[nr]\|MED26[hs] |
| AMEX60DDU001028947 | AMEX60DDU001028947 |
| AMEX60DD000991 | LOC115100900[nr] |
| AMEX60DD009558 | RABGGTA |
| AMEX60DDU001018586 | VMD2[nr] |
| AMEX60DD036039 | AMEX60DD036039 |
| AMEX60DD032630 | GAREM2 |
| AMEX60DDU001004409 | AMEX60DDU001004409 |

| | |
|---|---|
| AMEX60DD048499 | AMEX60DD048499 |
| AMEX60DD041385 | CREB3[nr]\|CREB3L3[hs] |
| AMEX60DDU001021248 | AMEX60DDU001021248 |
| AMEX60DD046902 | LOC106576363[nr] |
| AMEX60DDU001031690 | AMEX60DDU001031690 |
| AMEX60DD024888 | VASP |
| AMEX60DD002258 | AMEX60DD002258 |
| AMEX60DD028807 | YIPF5 |
| AMEX60DDU001003756 | AMEX60DDU001003756 |
| AMEX60DDU001007868 | LOC112543511[nr] |
| AMEX60DD048827 | COMMD6 |
| AMEX60DD046314 | H355_009450[nr]\|EXOC6B[hs] |
| AMEX60DDU001038868 | AMEX60DDU001038868 |
| AMEX60DDU001000280 | OXNAD1 |
| AMEX60DDU001004049 | AMEX60DDU001004049 |
| AMEX60DD040039 | CPNE3[nr]\|CPNE1[hs] |
| AMEX60DD016392 | AMEX60DD016392 |
| AMEX60DD026537 | AMEX60DD026537 |
| AMEX60DD050787 | AMEX60DD050787 |
| AMEX60DD003147 | TFRC |
| AMEX60DDU001041438 | LOC102356084[nr] |
| AMEX60DD048040 | DR999_PMT13042[nr]\|TGFBRAP1[hs] |
| AMEX60DD019130 | TGFBR3 |
| AMEX60DD043428 | AMEX60DD043428 |
| AMEX60DD006098 | SYNC |
| AMEX60DD038585 | AMEX60DD038585 |
| AMEX60DD040928 | LOC101951569[nr] |
| AMEX60DD006048 | LOC103055937[nr] |
| AMEX60DDU001036903 | AMEX60DDU001036903 |
| AMEX60DD010633 | AMEX60DD010633 |
| AMEX60DD027994 | AMEX60DD027994 |
| AMEX60DD016747 | UBA2 |
| AMEX60DDU001005616 | AMEX60DDU001005616 |
| AMEX60DDU001013879 | AMEX60DDU001013879 |
| AMEX60DD029073 | CTNNA1 |
| AMEX60DD032376 | LOC108803380[nr]\|ZNF568[hs] |
| AMEX60DD016908 | AMEX60DD016908 |
| AMEX60DD020400 | LOC105481505[nr]\|RNPS1[hs] |
| AMEX60DD049682 | AMEX60DD049682 |
| AMEX60DDU001031697 | AMEX60DDU001031697 |
| AMEX60DDU001029174 | LOC114595149[nr] |
| AMEX60DD045001 | AMEX60DD045001 |
| AMEX60DD007778 | IKBIP |
| AMEX60DD019092 | ZNF326 |
| AMEX60DD054797 | CPD |

| | |
|---|---|
| AMEX60DDU001006464 | AMEX60DDU001006464 |
| AMEX60DDU001026855 | AMEX60DDU001026855 |
| AMEX60DDU001031625 | AMEX60DDU001031625 |
| AMEX60DD002010 | DNER |
| AMEX60DDU001035191 | AMEX60DDU001035191 |
| AMEX60DD004392 | PHRF1 |
| AMEX60DDU001028500 | LOC102934264[nr] |
| AMEX60DD050469 | SURF4 |
| AMEX60DDU001033251 | AMEX60DDU001033251 |
| AMEX60DD032309 | AMEX60DD032309 |
| AMEX60DD021478 | AMEX60DD021478 |
| AMEX60DD014714 | LOC104550200[nr]\|PRPF3[hs] |
| AMEX60DD046114 | KDM3A |
| AMEX60DDU001038121 | AMEX60DDU001038121 |
| AMEX60DD023413 | YWHAQ[hs] |
| AMEX60DD010574 | SRSF2[nr] |
| AMEX60DDU001030650 | AMEX60DDU001030650 |
| AMEX60DD050728 | VAV2 |
| AMEX60DD006865 | D4764_14G0004430[nr] |
| AMEX60DD027072 | AMEX60DD027072 |
| AMEX60DDU001029698 | AMEX60DDU001029698 |
| AMEX60DD000691 | MAPKAPK5 |
| AMEX60DD008000 | IMPDH1.L[nr]\|IMPDH1[hs] |
| AMEX60DD004416 | GATD1 |
| AMEX60DDU001033861 | AMEX60DDU001033861 |
| AMEX60DD005787 | NIPAL3 |
| AMEX60DDU001013894 | LOC106705729[nr] |
| AMEX60DD047789 | SHOX |
| AMEX60DD000754 | UNG |
| AMEX60DD032117 | LOC114587558[nr]\|SLC25A23[hs] |
| AMEX60DDU001012176 | FQN60_016711[nr] |
| AMEX60DD025386 | D4764_06G0006160[nr] |
| AMEX60DD010471 | AMEX60DD010471 |
| AMEX60DD031234 | AMEX60DD031234 |
| AMEX60DD030923 | CDR2L |
| AMEX60DD021267 | LOC101935204[nr]\|UQCRC2[hs] |
| AMEX60DD035744 | PAK5 |
| AMEX60DD020050 | MED8 |
| AMEX60DDU001014401 | AMEX60DDU001014401 |
| AMEX60DD014141 | AMEX60DD014141 |
| AMEX60DDU001011827 | APOLD1 |
| AMEX60DDU001004360 | AMEX60DDU001004360 |
| AMEX60DDU001001934 | AMEX60DDU001001934 |
| AMEX60DDU001039005 | AMEX60DDU001039005 |
| AMEX60DDU001006910 | AMEX60DDU001006910 |

| | |
| --- | --- |
| AMEX60DDU001008470 | LOC112547415[nr] |
| AMEX60DDU001001656 | LOC115581102[nr] |
| AMEX60DD012104 | LOC115090102[nr]\|EXD2[hs] |
| AMEX60DD033685 | AMEX60DD033685 |
| AMEX60DDU001020517 | AMEX60DDU001020517 |
| AMEX60DD041036 | GRINA.L[nr]\|GRINA[hs] |
| AMEX60DDU001028837 | AB205_0052830[nr]\|KIF5A[hs] |
| AMEX60DDU001038780 | AMEX60DDU001038780 |
| AMEX60DDU001020918 | AMEX60DDU001020918 |
| AMEX60DD000538 | AMEX60DD000538 |
| AMEX60DD020877 | CSKMT.L[nr] |
| AMEX60DDU001025304 | AMEX60DDU001025304 |
| AMEX60DD010930 | DR999_PMT21473[nr]\|NRM[hs] |
| AMEX60DD027172 | AMEX60DD027172 |
| AMEX60DD045132 | GUCY1B1 |
| AMEX60DD018856 | SLC35A3 |
| AMEX60DD048636 | LANCL3 |
| AMEX60DD047773 | LOC112984969[nr]\|SLC9A7[hs] |
| AMEX60DD003638 | FAN1 |
| AMEX60DD009814 | LOC115074610[nr] |
| AMEX60DD037663 | DR999_PMT14402[nr]\|XPNPEP2[hs] |
| AMEX60DD025973 | COPS3[nr] |
| AMEX60DDU001040184 | AMEX60DDU001040184 |
| AMEX60DDU001001411 | AMEX60DDU001001411 |
| AMEX60DDU001015519 | AMEX60DDU001015519 |
| AMEX60DD033129 | D5F01_LYC25363[nr] |
| AMEX60DDU001010962 | AMEX60DDU001010962 |
| AMEX60DDU001034334 | LOC112545658[nr] |
| AMEX60DD043263 | RASEF |
| AMEX60DDU001016271 | AMEX60DDU001016271 |
| AMEX60DD031597 | AMEX60DD031597 |
| AMEX60DDU001038594 | AMEX60DDU001038594 |
| AMEX60DD046519 | AMEX60DD046519 |
| AMEX60DD034771 | KAT14 |
| AMEX60DD031535 | LOC112551351[nr] |
| AMEX60DD002852 | LOC115092645[nr]\|TNFRSF10B[hs] |
| AMEX60DDU001001617 | AMEX60DDU001001617 |
| AMEX60DD004971 | AMEX60DD004971 |
| AMEX60DD054048 | IFT20 |
| AMEX60DDU001028424 | CABP1 |
| AMEX60DD042582 | FAM172A |
| AMEX60DDU001022046 | LOC112547415[nr] |
| AMEX60DDU001010016 | CDK4 |
| AMEX60DDU001023697 | AMEX60DDU001023697 |
| AMEX60DDU001038712 | AMEX60DDU001038712 |

| | |
| --- | --- |
| AMEX60DDU001038471 | AMEX60DDU001038471 |
| AMEX60DD008203 | CAND1 |
| AMEX60DD049508 | LOC102368067[nr]\|BIRC3[hs] |
| AMEX60DD005918 | AMEX60DD005918 |
| AMEX60DD018853 | AMEX60DD018853 |
| AMEX60DD022831 | LOC115473957[nr]\|KCTD12[hs] |
| AMEX60DDU001031798 | LOC108876640[nr] |
| AMEX60DD043894 | ZNF326 |
| AMEX60DDU001032550 | LOC101943064[nr]\|SLFN13[hs] |
| AMEX60DD000476 | DRG1 |
| AMEX60DD028767 | BLCAP |
| AMEX60DD050462 | MED22 |
| AMEX60DD001507 | VWA5B2 |
| AMEX60DD006346 | AMEX60DD006346 |
| AMEX60DDU001019556 | AMEX60DDU001019556 |
| AMEX60DDU001014228 | LOC112543511[nr] |
| AMEX60DDU001011291 | LOC115403625[nr]\|ERVI-1[hs] |
| AMEX60DDU001001134 | AMEX60DDU001001134 |
| AMEX60DDU001018750 | AMEX60DDU001018750 |
| AMEX60DDU001039973 | AMEX60DDU001039973 |
| AMEX60DDU001013142 | AMEX60DDU001013142 |
| AMEX60DD014919 | SBP1[nr]\|SELENBP1[hs] |
| AMEX60DD012275 | LOC108801961[nr] |
| AMEX60DD007950 | AMEX60DD007950 |
| AMEX60DD041598 | UBE2R2 |
| AMEX60DD002912 | AMEX60DD002912 |
| AMEX60DDU001032310 | AMEX60DDU001032310 |
| AMEX60DD011370 | GOLGA5 |
| AMEX60DDU001023410 | DHX36.S[nr] |
| AMEX60DDU001041763 | AMEX60DDU001041763 |
| AMEX60DDU001014770 | CCDC57[nr] |
| AMEX60DDU001021353 | LOC106702022[nr]\|ENV[hs] |
| AMEX60DD003868 | PARP6 |
| AMEX60DD056464 | LOC104287732[nr]\|ZNF845[hs] |
| AMEX60DD046502 | AMEX60DD046502 |
| AMEX60DDU001026079 | AMEX60DDU001026079 |
| AMEX60DDU001040344 | AMEX60DDU001040344 |
| AMEX60DDU001003764 | AMEX60DDU001003764 |
| AMEX60DDU001004811 | AMEX60DDU001004811 |
| AMEX60DDU001024827 | AMEX60DDU001024827 |
| AMEX60DD000338 | DV515_00011444[nr]\|DERL2[hs] |
| AMEX60DDU001039856 | AMEX60DDU001039856 |
| AMEX60DD043449 | LOC115481765[nr]\|GLYATL2[hs] |
| AMEX60DD026747 | LOC106702273[nr]\|ENV[hs] |
| AMEX60DDU001025446 | AMEX60DDU001025446 |

| | |
| --- | --- |
| AMEX60DDU001036894 | PARPI_0033309[nr] |
| AMEX60DD051825 | LOC110538723[nr] |
| AMEX60DD055803 | LOC114595149[nr] |
| AMEX60DD018003 | LOC114667313[nr]\|ZNF93[hs] |
| AMEX60DDU001000708 | AMEX60DDU001000708 |
| AMEX60DD006899 | KDM5A |
| AMEX60DD051575 | AMEX60DD051575 |
| AMEX60DD025633 | DNASE1L1 |
| AMEX60DD016469 | AMEX60DD016469 |
| AMEX60DD009966 | PHB |
| AMEX60DDU001025886 | AMEX60DDU001025886 |
| AMEX60DD020816 | GFER.L[nr]\|GFER[hs] |
| AMEX60DD031851 | E1301_TTI005140[nr] |
| AMEX60DD035707 | DNAJC17 |
| AMEX60DD026180 | D9C73_014044[nr]\|ASIC1[hs] |
| AMEX60DDU001027672 | AMEX60DDU001027672 |
| AMEX60DDU001007923 | AMEX60DDU001007923 |
| AMEX60DD045165 | ETFDH |
| AMEX60DD052117 | VPS13D |
| AMEX60DDU001004909 | AMEX60DDU001004909 |
| AMEX60DDU001006606 | LOC100158321[nr] |
| AMEX60DDU001017642 | AMEX60DDU001017642 |
| AMEX60DD045449 | FRG1 |
| AMEX60DDU001011081 | AMEX60DDU001011081 |
| AMEX60DD004678 | GTF2H1 |
| AMEX60DD000492 | MLEC |
| AMEX60DD001582 | LOC102462789[nr]\|NLGN1[hs] |
| AMEX60DDU001034930 | AMEX60DDU001034930 |
| AMEX60DD010623 | AMEX60DD010623 |
| AMEX60DDU001041170 | AMEX60DDU001041170 |
| AMEX60DD012273 | AMEX60DD012273 |
| AMEX60DD037749 | CSTF2 |
| AMEX60DDU001025485 | AMEX60DDU001025485 |
| AMEX60DD040123 | AMEX60DD040123 |
| AMEX60DD036170 | BROX |
| AMEX60DD034774 | MGME1 |
| AMEX60DDU001002044 | AMEX60DDU001002044 |
| AMEX60DD037034 | AMER1 |
| AMEX60DD026841 | PIANP |
| AMEX60DD000690 | AMEX60DD000690 |
| AMEX60DD028000 | AMEX60DD028000 |
| AMEX60DDU001042176 | LOC115460730[nr] |
| AMEX60DD023234 | JAGN1 |
| AMEX60DD043451 | SMIM19 |
| AMEX60DDU001002022 | AMEX60DDU001002022 |

| | |
|---|---|
| AMEX60DDU001019387 | XELAEV_18019279MG[nr] |
| AMEX60DDU001029043 | AMEX60DDU001029043 |
| AMEX60DDU001012246 | AMEX60DDU001012246 |
| AMEX60DDU001034459 | AMEX60DDU001034459 |
| AMEX60DDU001032483 | AMEX60DDU001032483 |
| AMEX60DD040061 | TMEM64 |
| AMEX60DD032904 | AMEX60DD032904 |
| AMEX60DD004154 | LOC115460671[nr]\|RERGL[hs] |
| AMEX60DD036390 | MDGA1 |
| AMEX60DD051500 | AMEX60DD051500 |
| AMEX60DDU001038411 | LOC102462795[nr] |
| AMEX60DDU001016908 | AMEX60DDU001016908 |
| AMEX60DD009723 | LOC115463696[nr]\|TACO1[hs] |
| AMEX60DDU001039044 | AMEX60DDU001039044 |
| AMEX60DDU001017846 | AMEX60DDU001017846 |
| AMEX60DDU001030796 | AMEX60DDU001030796 |
| AMEX60DDU001017939 | D9C73_027807[nr] |
| AMEX60DDU001034235 | AMEX60DDU001034235 |
| AMEX60DDU001030683 | AMEX60DDU001030683 |
| AMEX60DDU001001834 | AMEX60DDU001001834 |
| AMEX60DDU001009698 | VMD2[nr] |
| AMEX60DD005602 | GPR3[nr]\|GPR12[hs] |
| AMEX60DD030017 | DR999_PMT05847[nr]\|FABP6[hs] |
| AMEX60DDU001014010 | LOC108783928[nr] |
| AMEX60DDU001036433 | AMEX60DDU001036433 |
| AMEX60DDU001029680 | AMEX60DDU001029680 |
| AMEX60DDU001003719 | AMEX60DDU001003719 |
| AMEX60DDU001023828 | ROHU_019343[nr]\|ENV[hs] |
| AMEX60DD006691 | PLEKHA5 |
| AMEX60DDU001002032 | AMEX60DDU001002032 |
| AMEX60DD003270 | UBR3 |
| AMEX60DDU001012541 | AMEX60DDU001012541 |
| AMEX60DD004179 | HAPLN3.L[nr]\|HAPLN3[hs] |
| AMEX60DDU001020072 | AMEX60DDU001020072 |
| AMEX60DD010363 | LOC115468312[nr]\|TRIM39[hs] |
| AMEX60DDU001028719 | AMEX60DDU001028719 |
| AMEX60DDU001008577 | AMEX60DDU001008577 |
| AMEX60DD039375 | AMEX60DD039375 |
| AMEX60DDU001019128 | AMEX60DDU001019128 |
| AMEX60DD007075 | PRDM4 |
| AMEX60DD033449 | FBXO9 |
| AMEX60DDU001039826 | AMEX60DDU001039826 |
| AMEX60DDU001006152 | LOC115084331[nr]\|ABCB5[hs] |
| AMEX60DD007371 | TMX2 |
| AMEX60DDU001002892 | AMEX60DDU001002892 |

| | |
|---|---|
| AMEX60DD040709 | LOC108798051[nr] |
| AMEX60DDU001023058 | AMEX60DDU001023058 |
| AMEX60DD046925 | NDC80 |
| AMEX60DD054300 | KCTD7 |
| AMEX60DD016889 | AMEX60DD016889 |
| AMEX60DD047135 | AMEX60DD047135 |
| AMEX60DD027111 | LOC109202625[nr] |
| AMEX60DD023456 | ZXDC |
| AMEX60DD014766 | BNIPL |
| AMEX60DDU001033985 | AMEX60DDU001033985 |
| AMEX60DDU001036725 | AMEX60DDU001036725 |
| AMEX60DD043585 | SARAF |
| AMEX60DDU001042004 | AMEX60DDU001042004 |
| AMEX60DDU001033317 | AMEX60DDU001033317 |
| AMEX60DD026081 | LOC115465779[nr] |
| AMEX60DD019746 | ATPAF1 |
| AMEX60DDU001002340 | SETX |
| AMEX60DDU001023099 | AMEX60DDU001023099 |
| AMEX60DDU001038071 | AMEX60DDU001038071 |
| AMEX60DD025482 | AMEX60DD025482 |
| AMEX60DDU001002214 | AMEX60DDU001002214 |
| AMEX60DD008671 | AMEX60DD008671 |
| AMEX60DD034381 | SYNE1 |
| AMEX60DDU001025157 | AMEX60DDU001025157 |
| AMEX60DD036186 | LOC114162038[nr] |
| AMEX60DD055375 | AMEX60DD055375 |
| AMEX60DD011830 | NIN |
| AMEX60DDU001020815 | AMEX60DDU001020815 |
| AMEX60DD018078 | AMEX60DD018078 |
| AMEX60DDU001008623 | AMEX60DDU001008623 |
| AMEX60DDU001017423 | AMEX60DDU001017423 |
| AMEX60DD032043 | AMEX60DD032043 |
| AMEX60DD028040 | AMEX60DD028040 |
| AMEX60DD034294 | SF3B5 |
| AMEX60DDU001000780 | LOC102461666[nr] |
| AMEX60DD018732 | YWHAE |
| AMEX60DD026513 | AMEX60DD026513 |
| AMEX60DD008593 | LOC107111207[nr]\|CPNE5[hs] |
| AMEX60DD040905 | LOC115467692[nr]\|HARBI1[hs] |
| AMEX60DDU001009894 | LOC114569086[nr] |
| AMEX60DD037638 | POF1B |
| AMEX60DD024608 | SPTBN4 |
| AMEX60DDU001020479 | AMEX60DDU001020479 |
| AMEX60DD051892 | PSAP |
| AMEX60DDU001007655 | AMEX60DDU001007655 |

| | |
|---|---|
| AMEX60DDU001010594 | AMEX60DDU001010594 |
| AMEX60DD037447 | AMEX60DD037447 |
| AMEX60DD000279 | LOC107125085[nr]\|IGLV[hs] |
| AMEX60DD016308 | AMEX60DD016308 |
| AMEX60DD022638 | NOD1 |
| AMEX60DD010802 | ZBTB22 |
| AMEX60DD012271 | AMEX60DD012271 |
| AMEX60DDU001036398 | AMEX60DDU001036398 |
| AMEX60DDU001002300 | AMEX60DDU001002300 |
| AMEX60DD038502 | ND5 |
| AMEX60DD008214 | HELB |
| AMEX60DDU001008095 | STX3 |
| AMEX60DD039909 | AMEX60DD039909 |
| AMEX60DD027654 | LOC104525956[nr]\|STK4[hs] |
| AMEX60DD017481 | L1TD1-LIKE[nr] |
| AMEX60DDU001006026 | AMEX60DDU001006026 |
| AMEX60DD032209 | LOC102748045[nr]\|VAV1[hs] |
| AMEX60DDU001007253 | AMEX60DDU001007253 |
| AMEX60DDU001021976 | AMEX60DDU001021976 |
| AMEX60DD008140 | SFMBT2 |
| AMEX60DD037734 | D9C73_028124[nr] |
| AMEX60DD018622 | RGS16 |
| AMEX60DDU001031929 | AMEX60DDU001031929 |
| AMEX60DDU001038746 | AMEX60DDU001038746 |
| AMEX60DDU001022184 | DPX16_23792[nr]\|ENV[hs] |
| AMEX60DDU001035203 | ECD |
| AMEX60DDU001002170 | AMEX60DDU001002170 |
| AMEX60DDU001005341 | AMEX60DDU001005341 |
| AMEX60DDU001001595 | AMEX60DDU001001595 |
| AMEX60DD054762 | UBC |
| AMEX60DD015688 | LRRC71[hs] |
| AMEX60DD005323 | LOC115079050[nr]\|RAPSN[hs] |
| AMEX60DD006860 | AMEX60DD006860 |
| AMEX60DD035198 | RGS7 |
| AMEX60DDU001001522 | AMEX60DDU001001522 |
| AMEX60DDU001009593 | AMEX60DDU001009593 |
| AMEX60DDU001001180 | AMEX60DDU001001180 |
| AMEX60DD003573 | HDGFL3 |
| AMEX60DDU001016314 | METTL9 |
| AMEX60DDU001032454 | AMEX60DDU001032454 |
| AMEX60DDU001041595 | AMEX60DDU001041595 |
| AMEX60DD013487 | E1301_TTI013651[nr] |
| AMEX60DDU001038771 | AMEX60DDU001038771 |
| AMEX60DD023107 | PRDM9 |
| AMEX60DDU001007309 | AMEX60DDU001007309 |

| | |
| --- | --- |
| AMEX60DD043223 | NTRK2 |
| AMEX60DD042937 | CHSY3[hs] |
| AMEX60DDU001004602 | LOC112846851[nr] |
| AMEX60DD038770 | ATPSCKMT |
| AMEX60DD037761 | TRMT2B |
| AMEX60DDU001018278 | ENPP4[nr] |
| AMEX60DD012836 | LOC115815443[nr]\|PEG10[hs] |
| AMEX60DD015682 | AMEX60DD015682 |
| AMEX60DD049100 | EPSTI1[nr] |
| AMEX60DDU001001593 | AMEX60DDU001001593 |
| AMEX60DD040594 | CHRAC1 |
| AMEX60DD034993 | CNKSR3 |
| AMEX60DD044850 | ANKRD50 |
| AMEX60DD034953 | ZDHHC14 |
| AMEX60DDU001015011 | AMEX60DDU001015011 |
| AMEX60DD045896 | LOC104532456[nr]\|CRMP1[hs] |
| AMEX60DDU001029315 | AMEX60DDU001029315 |
| AMEX60DD028692 | CTNNBL1 |
| AMEX60DD013959 | TMEM161A |
| AMEX60DD005921 | AMEX60DD005921 |
| AMEX60DDU001026869 | AMEX60DDU001026869 |
| AMEX60DDU001010093 | LOC108885646[nr] |
| AMEX60DDU001015077 | AMEX60DDU001015077 |
| AMEX60DD053519 | AMEX60DD053519 |
| AMEX60DD044872 | AMEX60DD044872 |
| AMEX60DD029265 | DNAL4 |
| AMEX60DDU001026568 | AMEX60DDU001026568 |
| AMEX60DD037367 | SLITRK4 |
| AMEX60DD019701 | AMEX60DD019701 |
| AMEX60DDU001027353 | LOC108698892[nr] |
| AMEX60DD018850 | LOC112119376[nr]\|LRRC39[hs] |
| AMEX60DD030674 | AMEX60DD030674 |
| AMEX60DD054638 | INTS2 |
| AMEX60DDU001022260 | LOC113748120[nr] |
| AMEX60DD022278 | ITGB8 |
| AMEX60DD039020 | ELP2 |
| AMEX60DDU001021341 | AMEX60DDU001021341 |
| AMEX60DD017911 | LOC115076229[nr]\|IRGC[hs] |
| AMEX60DDU001038128 | PARPI_0009866[nr] |
| AMEX60DD016042 | LUC7L3 |
| AMEX60DDU001013992 | AMEX60DDU001013992 |
| AMEX60DDU001013110 | AMEX60DDU001013110 |
| AMEX60DDU001016483 | LOC106702273[nr]\|ENV[hs] |
| AMEX60DD055201 | AMEX60DD055201 |
| AMEX60DDU001008594 | AMEX60DDU001008594 |

| | |
| --- | --- |
| AMEX60DDU001022037 | AMEX60DDU001022037 |
| AMEX60DDU001033990 | AMEX60DDU001033990 |
| AMEX60DD006322 | ST7 |
| AMEX60DDU001009752 | AMEX60DDU001009752 |
| AMEX60DD017122 | AMEX60DD017122 |
| AMEX60DDU001036821 | AMEX60DDU001036821 |
| AMEX60DDU001039463 | AMEX60DDU001039463 |
| AMEX60DD035835 | DR999_PMT16368[nr]\|PCSK2[hs] |
| AMEX60DD012147 | PARPI_0013916[nr]\|C15ORF41[hs] |
| AMEX60DD035709 | LOC115086957[nr]\|MCM8[hs] |
| AMEX60DD029201 | TNRC6B |
| AMEX60DD009090 | STK31 |
| AMEX60DDU001009454 | LOC104258882[nr]\|CCDC3[hs] |
| AMEX60DDU001027255 | LOC110090880[nr] |
| AMEX60DD042334 | AMEX60DD042334 |
| AMEX60DDU001031771 | AMEX60DDU001031771 |
| AMEX60DD028943 | AMEX60DD028943 |
| AMEX60DD030843 | FBF1 |
| AMEX60DD055404 | VWC2L |
| AMEX60DD037007 | AMEX60DD037007 |
| AMEX60DDU001041529 | AMEX60DDU001041529 |
| AMEX60DDU001007789 | LOC115816455[nr] |
| AMEX60DD025707 | FBXL18 |
| AMEX60DDU001036391 | AMEX60DDU001036391 |
| AMEX60DD011648 | LYPA_23C010237[nr]\|GNG2[hs] |
| AMEX60DDU001024460 | AMEX60DDU001024460 |
| AMEX60DD004661 | LOC115468950[nr] |
| AMEX60DD028693 | VSTM2L |
| AMEX60DDU001025648 | AMEX60DDU001025648 |
| AMEX60DDU001027531 | LOC102462795[nr] |
| AMEX60DDU001008147 | LOC102946513[nr]\|TMEM176B[hs] |
| AMEX60DD055259 | PGAP1 |
| AMEX60DDU001010581 | AMEX60DDU001010581 |
| AMEX60DD025247 | PYGM |
| AMEX60DD053552 | SNX19 |
| AMEX60DDU001025288 | ROHU_000406[nr] |
| AMEX60DD042418 | LOC114020930[nr] |
| AMEX60DDU001041839 | AMEX60DDU001041839 |
| AMEX60DDU001008206 | ZMYM4[nr] |
| AMEX60DDU001023700 | AMEX60DDU001023700 |
| AMEX60DD011380 | AMEX60DD011380 |
| AMEX60DD033067 | TDRD15 |
| AMEX60DD023284 | LOC102097411[nr] |
| AMEX60DD053948 | BUD13 |
| AMEX60DDU001018571 | AMEX60DDU001018571 |

| | |
|---|---|
| AMEX60DD006428 | TSPO |
| AMEX60DD039009 | ALG2 |
| AMEX60DDU001003090 | NAP1L1.S[nr] |
| AMEX60DD007826 | CDK17.L[nr]\|CDK17[hs] |
| AMEX60DD042990 | LOC115100073[nr]\|KLHDC3[hs] |
| AMEX60DD004577 | PSMD13[nr] |
| AMEX60DD045901 | JAKMIP1 |
| AMEX60DDU001023549 | AMEX60DDU001023549 |
| AMEX60DDU001024917 | UY3_18302[nr] |
| AMEX60DD047026 | AMEX60DD047026 |
| AMEX60DD034183 | FAM162B |
| AMEX60DDU001007777 | AMEX60DDU001007777 |
| AMEX60DD010154 | CDC6.S[nr]\|CDC6[hs] |
| AMEX60DDU001024690 | AMEX60DDU001024690 |
| AMEX60DD020731 | LOC115476750[nr]\|SSTR5[hs] |
| AMEX60DD025229 | FIBP |
| AMEX60DD030898 | GSONMT00027580001[nr]\|LOC340211[hs] |
| AMEX60DD049615 | FOLH1B[nr]\|NAALAD2[hs] |
| AMEX60DD033293 | LOC104162715[nr]\|KIDINS220[hs] |
| AMEX60DD014744 | LOC115078508[nr]\|CTSK[hs] |
| AMEX60DDU001034447 | AMEX60DDU001034447 |
| AMEX60DDU001026116 | AMEX60DDU001026116 |
| AMEX60DD037950 | AMEX60DD037950 |
| AMEX60DDU001010112 | AMEX60DDU001010112 |
| AMEX60DD042067 | ITGA1[nr] |
| AMEX60DD053686 | TMPRSS5 |
| AMEX60DD044287 | FAM241A |
| AMEX60DDU001040976 | AMEX60DDU001040976 |
| AMEX60DDU001033790 | AMEX60DDU001033790 |
| AMEX60DDU001027533 | AMEX60DDU001027533 |
| AMEX60DD052785 | ENTPD7 |
| AMEX60DD056086 | LOC104031863[nr]\|MYLK[hs] |
| AMEX60DD028438 | AMEX60DD028438 |
| AMEX60DDU001026207 | AMEX60DDU001026207 |
| AMEX60DDU001020917 | AMEX60DDU001020917 |
| AMEX60DD029320 | LOC115474616[nr]\|MPST[hs] |
| AMEX60DDU001035841 | AMEX60DDU001035841 |
| AMEX60DDU001012882 | AMEX60DDU001012882 |
| AMEX60DDU001009361 | AMEX60DDU001009361 |
| AMEX60DD035005 | DDO |
| AMEX60DD041835 | LMAN1 |
| AMEX60DD043853 | HELQ |
| AMEX60DD003993 | AMEX60DD003993 |
| AMEX60DDU001027236 | AMEX60DDU001027236 |
| AMEX60DD031940 | DR999_PMT16460[nr]\|DNASE2[hs] |

| | |
| --- | --- |
| AMEX60DD047193 | DYRK1A |
| AMEX60DDU001011693 | AMEX60DDU001011693 |
| AMEX60DD047916 | AMEX60DD047916 |
| AMEX60DDU001041894 | AMEX60DDU001041894 |
| AMEX60DD017060 | IPO11 |
| AMEX60DD054829 | SEZ6 |
| AMEX60DDU001015123 | TXNDC17[nr] |
| AMEX60DD039608 | B4GALT6 |
| AMEX60DDU001010620 | AMEX60DDU001010620 |
| AMEX60DD026222 | AMEX60DD026222 |
| AMEX60DD013326 | LOC110088292[nr] |
| AMEX60DD037071 | AMEX60DD037071 |
| AMEX60DD016049 | LGI1 |
| AMEX60DD032651 | SELENOI |
| AMEX60DD046613 | LOC101945713[nr]\|ZNF347[hs] |
| AMEX60DD007396 | LOC116219103[nr] |
| AMEX60DDU001030585 | AMEX60DDU001030585 |
| AMEX60DD010447 | AMEX60DD010447 |
| AMEX60DD029604 | DR999_PMT14082[nr] |
| AMEX60DD034704 | RNF146 |
| AMEX60DD052999 | INA |
| AMEX60DD056369 | D9C73_000720[nr] |
| AMEX60DD054709 | GLOD4 |
| AMEX60DD037723 | PCDH11X |
| AMEX60DDU001008922 | SPIRE2_0[nr] |
| AMEX60DD008474 | AMEX60DD008474 |
| AMEX60DDU001016116 | AMEX60DDU001016116 |
| AMEX60DD034750 | SLC24A3[nr] |
| AMEX60DDU001008180 | AMEX60DDU001008180 |
| AMEX60DDU001013034 | AMEX60DDU001013034 |
| AMEX60DDU001033269 | AMEX60DDU001033269 |
| AMEX60DD023278 | KLHDC8B |
| AMEX60DD022733 | AMEX60DD022733 |
| AMEX60DD019014 | DDAH1[nr] |
| AMEX60DDU001020486 | AMEX60DDU001020486 |
| AMEX60DDU001032213 | LOC112434564[nr] |
| AMEX60DD056708 | AMEX60DD056708 |
| AMEX60DD052725 | AMEX60DD052725 |
| AMEX60DD009510 | AP1G2[nr]\|AP1G1[hs] |
| AMEX60DDU001010576 | AMEX60DDU001010576 |
| AMEX60DD018281 | AMEX60DD018281 |
| AMEX60DD028457 | AMEX60DD028457 |
| AMEX60DD040635 | AMEX60DD040635 |
| AMEX60DD045961 | AMEX60DD045961 |
| AMEX60DD029957 | PRPH |

| | |
| --- | --- |
| AMEX60DDU001021042 | ROHU_007131[nr] |
| AMEX60DD042601 | TTC37 |
| AMEX60DD055873 | LOC115469652[nr] |
| AMEX60DDU001011807 | AMEX60DDU001011807 |
| AMEX60DDU001024057 | LOC115372353[nr] |
| AMEX60DD050764 | AMEX60DD050764 |
| AMEX60DDU001022161 | AMEX60DDU001022161 |
| AMEX60DDU001025576 | AMEX60DDU001025576 |
| AMEX60DD028049 | AMEX60DD028049 |
| AMEX60DDU001010352 | AMEX60DDU001010352 |
| AMEX60DD004530 | AMEX60DD004530 |
| AMEX60DDU001032868 | LOC115635630[nr] |
| AMEX60DD016913 | AMEX60DD016913 |
| AMEX60DDU001005006 | NUP85 |
| AMEX60DD018141 | TOMM40 |
| AMEX60DDU001024578 | AMEX60DDU001024578 |
| AMEX60DDU001031190 | AMEX60DDU001031190 |
| AMEX60DD037996 | LOC115006618[nr] |
| AMEX60DD017294 | XB5748694[PROVISIONAL:CDC42EP4][nr]\|CDC42EP5[hs] |
| AMEX60DD017294 | XB5748694[PROVISIONAL:CDC42EP4][nr]\|CDC42EP1[hs] |
| AMEX60DDU001012366 | HBG2[hs] |
| AMEX60DDU001032278 | LOC112846876[nr] |
| AMEX60DDU001024993 | AMEX60DDU001024993 |
| AMEX60DDU001009542 | AMEX60DDU001009542 |
| AMEX60DD053578 | LLAP_18274[nr] |
| AMEX60DD012907 | AMEX60DD012907 |
| AMEX60DD031915 | TNPO2 |
| AMEX60DD021155 | AMEX60DD021155 |
| AMEX60DDU001032838 | UY3_00081[nr] |
| AMEX60DDU001037117 | AMEX60DDU001037117 |
| AMEX60DD042744 | CAMK4 |
| AMEX60DDU001024555 | AMEX60DDU001024555 |
| AMEX60DD042992 | AMEX60DD042992 |
| AMEX60DDU001017703 | LOC112543511[nr] |
| AMEX60DD042460 | AMEX60DD042460 |
| AMEX60DDU001015538 | E1301_TTI023775[nr] |
| AMEX60DD036430 | MRPS18A.L[nr]\|MRPS18A[hs] |
| AMEX60DD002406 | EOD39_5636[nr] |
| AMEX60DDU001026296 | AMEX60DDU001026296 |
| AMEX60DD002118 | AIRE |
| AMEX60DDU001023804 | LOC107983913[nr] |
| AMEX60DDU001015029 | AMEX60DDU001015029 |
| AMEX60DDU001003014 | AMEX60DDU001003014 |
| AMEX60DDU001023297 | AMEX60DDU001023297 |
| AMEX60DD002114 | LOC102940281[nr] |

| | |
| --- | --- |
| AMEX60DDU001016290 | AMEX60DDU001016290 |
| AMEX60DD032049 | CDKN2D |
| AMEX60DDU001038603 | AMEX60DDU001038603 |
| AMEX60DD004386 | LLAP_2835[nr] |
| AMEX60DDU001000977 | AMEX60DDU001000977 |
| AMEX60DDU001035629 | AMEX60DDU001035629 |
| AMEX60DD035913 | CALM2[nr]\|CALM1[hs] |
| AMEX60DD007092 | KDM7A |
| AMEX60DDU001009190 | AMEX60DDU001009190 |
| AMEX60DD024268 | N/A |
| AMEX60DD052006 | RGR |
| AMEX60DD016592 | EOD39_12479[nr]\|N4BP1[hs] |
| AMEX60DD042399 | HEXB.L[nr] |
| AMEX60DD043704 | AMEX60DD043704 |
| AMEX60DD009296 | AMEX60DD009296 |
| AMEX60DD010829 | AMEX60DD010829 |
| AMEX60DD018962 | FUBP1 |
| AMEX60DDU001035492 | AMEX60DDU001035492 |
| AMEX60DDU001040895 | AMEX60DDU001040895 |
| AMEX60DD044796 | AMEX60DD044796 |
| AMEX60DDU001017889 | AMEX60DDU001017889 |
| AMEX60DD042901 | AMEX60DD042901 |
| AMEX60DD020129 | LOC114789697[nr]\|ZNF658[hs] |
| AMEX60DD001128 | SUDS3 |
| AMEX60DD026919 | AMEX60DD026919 |
| AMEX60DDU001003242 | PHYPO_G00144010[nr] |
| AMEX60DD001177 | AMEX60DD001177 |
| AMEX60DD031718 | LOC115080667[nr]\|VCP[hs] |
| AMEX60DD036326 | RBKS |
| AMEX60DD037780 | PLP1 |
| AMEX60DDU001026559 | AMEX60DDU001026559 |
| AMEX60DD052555 | UY3_05177[nr]\|PCGF5[hs] |
| AMEX60DD008988 | PARPI_0009853[nr] |
| AMEX60DD056789 | LOC115643859[nr]\|ZNF570[hs] |
| AMEX60DD021687 | AMEX60DD021687 |
| AMEX60DD024286 | SIRT2 |
| AMEX60DD040055 | AMEX60DD040055 |
| AMEX60DDU001009829 | AMEX60DDU001009829 |
| AMEX60DDU001015329 | AMEX60DDU001015329 |
| AMEX60DDU001040765 | AMEX60DDU001040765 |
| AMEX60DD027691 | LOC107374453[nr] |
| AMEX60DD024724 | STRN4 |
| AMEX60DD042053 | EMB |
| AMEX60DD055454 | PRLH |
| AMEX60DDU001018164 | AMEX60DDU001018164 |

| | |
|---|---|
| AMEX60DD037504 | MBNL3 |
| AMEX60DD005005 | AMEX60DD005005 |
| AMEX60DD034465 | LOC115381268[nr] |
| AMEX60DDU001035538 | AMEX60DDU001035538 |
| AMEX60DDU001032544 | AMEX60DDU001032544 |
| AMEX60DD022544 | DR999_PMT17953[nr]\|CLCN5[hs] |
| AMEX60DD015577 | NRN1L |
| AMEX60DDU001027437 | LOC106702273[nr]\|ENV[hs] |
| AMEX60DDU001026318 | ROHU_007131[nr] |
| AMEX60DD005561 | LOC114595149[nr] |
| AMEX60DD008504 | AMEX60DD008504 |
| AMEX60DD003345 | UNC45A |
| AMEX60DDU001039549 | AMEX60DDU001039549 |
| AMEX60DD013548 | AMEX60DD013548 |
| AMEX60DDU001001313 | AMEX60DDU001001313 |
| AMEX60DDU001041648 | AMEX60DDU001041648 |
| AMEX60DDU001014397 | LOC106702273[nr]\|ERVI-1[hs] |
| AMEX60DDU001002915 | AMEX60DDU001002915 |
| AMEX60DDU001018315 | AMEX60DDU001018315 |
| AMEX60DD008974 | AMEX60DD008974 |
| AMEX60DDU001035214 | LOC115465513[nr] |
| AMEX60DDU001013169 | AMEX60DDU001013169 |
| AMEX60DD033705 | AMEX60DD033705 |
| AMEX60DD012406 | AMEX60DD012406 |
| AMEX60DD033665 | IRAK1BP1 |
| AMEX60DDU001037914 | VMD2[nr] |
| AMEX60DD000236 | SDF2L1 |
| AMEX60DDU001020315 | AMEX60DDU001020315 |
| AMEX60DD004787 | AMEX60DD004787 |
| AMEX60DD054522 | NLK |
| AMEX60DD040969 | LOC115476378[nr] |
| AMEX60DD055557 | LOC114814313[nr]\|HCG_22659[hs] |
| AMEX60DD038349 | PXDC1 |
| AMEX60DDU001024061 | AMEX60DDU001024061 |
| AMEX60DD036778 | LOC102934537[nr]\|ZNF3[hs] |
| AMEX60DD025594 | ARHGAP4 |
| AMEX60DD031853 | SHFL |
| AMEX60DDU001006898 | AMEX60DDU001006898 |
| AMEX60DDU001041967 | AMEX60DDU001041967 |
| AMEX60DD029994 | FMNL3 |
| AMEX60DD052125 | AMEX60DD052125 |
| AMEX60DDU001002215 | LOC109645918[nr]\|GALNT14[hs] |
| AMEX60DD056623 | LOC114763647[nr]\|ZNF850[hs] |
| AMEX60DDU001018118 | AMEX60DDU001018118 |
| AMEX60DDU001033438 | AMEX60DDU001033438 |

| | |
|---|---|
| AMEX60DD046460 | LOC108803380[nr]\|ZNF84[hs] |
| AMEX60DD028266 | LOC102692872[nr]\|PRF1[hs] |
| AMEX60DDU001037793 | LOC106531777[nr] |
| AMEX60DD023343 | NCKIPSD |
| AMEX60DD043371 | ACER2 |
| AMEX60DD000748 | SVOP |
| AMEX60DD048117 | PHKA2 |
| AMEX60DD008506 | LOC115081682[nr]\|ARHGEF40[hs] |
| AMEX60DDU001039540 | LOC112543511[nr] |
| AMEX60DDU001001549 | AMEX60DDU001001549 |
| AMEX60DD040797 | AMEX60DD040797 |
| AMEX60DD033436 | E1301_TTI003913[nr]\|LOC100130764[hs] |
| AMEX60DD028730 | AMEX60DD028730 |
| AMEX60DDU001034807 | AMEX60DDU001034807 |
| AMEX60DDU001036247 | LOC106702022[nr] |
| AMEX60DDU001013272 | AMEX60DDU001013272 |
| AMEX60DD054372 | RFFL[nr] |
| AMEX60DD020639 | NSMCE1 |
| AMEX60DD055533 | AMEX60DD055533 |
| AMEX60DD052314 | UBR4 |
| AMEX60DD049991 | AMEX60DD049991 |
| AMEX60DDU001005296 | AMEX60DDU001005296 |
| AMEX60DD050239 | AK1 |
| AMEX60DD039556 | AMEX60DD039556 |
| AMEX60DD045850 | AMEX60DD045850 |
| AMEX60DD002449 | LOC115088534[nr]\|HARBI1[hs] |
| AMEX60DD038874 | ANKS6 |
| AMEX60DD051138 | DR999_PMT02686[nr]\|SRM[hs] |
| AMEX60DDU001018654 | AMEX60DDU001018654 |
| AMEX60DDU001018197 | AMEX60DDU001018197 |
| AMEX60DD036614 | PRDM9[nr] |
| AMEX60DDU001010389 | AMEX60DDU001010389 |
| AMEX60DDU001003299 | PARPI_0017113[nr] |
| AMEX60DDU001042258 | AMEX60DDU001042258 |
| AMEX60DDU001028295 | AMEX60DDU001028295 |
| AMEX60DD000110 | ULK1 |
| AMEX60DDU001012367 | AMEX60DDU001012367 |
| AMEX60DD044885 | AMEX60DD044885 |
| AMEX60DD056059 | LOC115474513[nr]\|GPD1L[hs] |
| AMEX60DD037848 | AMEX60DD037848 |
| AMEX60DD001278 | LOC115092872[nr]\|PSAPL1[hs] |
| AMEX60DDU001036840 | LOC111190061[nr] |
| AMEX60DDU001007830 | LOC111559199[nr] |
| AMEX60DD002124 | SCLY |
| AMEX60DD003911 | ZBED9[hs] |

| | |
|---|---|
| AMEX60DD001951 | LOC115078221[nr]\|VWA5A[hs] |
| AMEX60DD027425 | ADNP |
| AMEX60DD021539 | HBA1[hs] |
| AMEX60DD027405 | LOC106527161[nr] |
| AMEX60DDU001024587 | AMEX60DDU001024587 |
| AMEX60DDU001019364 | AMEX60DDU001019364 |
| AMEX60DDU001008897 | AMEX60DDU001008897 |
| AMEX60DD044534 | MCUB |
| AMEX60DD039079 | LOC107983321[nr] |
| AMEX60DDU001020039 | AMEX60DDU001020039 |
| AMEX60DDU001004922 | PARPI_0025344[nr] |
| AMEX60DD033083 | RHOB |
| AMEX60DD023583 | ITPR1 |
| AMEX60DD011432 | MMAB[nr] |
| AMEX60DDU001026371 | AMEX60DDU001026371 |
| AMEX60DD046515 | TTC31 |
| AMEX60DD050707 | PPP1R26 |
| AMEX60DD034698 | AMEX60DD034698 |
| AMEX60DDU001040137 | AMEX60DDU001040137 |
| AMEX60DD044276 | DNAJB14 |
| AMEX60DD007863 | AMEX60DD007863 |
| AMEX60DDU001031922 | AMEX60DDU001031922 |
| AMEX60DDU001025258 | PARPI_0009705[nr] |
| AMEX60DD015368 | TK2 |
| AMEX60DDU001019857 | AMEX60DDU001019857 |
| AMEX60DDU001023661 | AMEX60DDU001023661 |
| AMEX60DD027443 | CEBPB[nr] |
| AMEX60DD024717 | DR999_PMT19403[nr]\|AP2S1[hs] |
| AMEX60DD031891 | TYK2 |
| AMEX60DDU001035425 | AMEX60DDU001035425 |
| AMEX60DDU001024816 | IP6K3[nr] |
| AMEX60DD005645 | AMEX60DD005645 |
| AMEX60DDU001001737 | AMEX60DDU001001737 |
| AMEX60DD029873 | STAT2[nr] |
| AMEX60DD006193 | LOC100619377[nr]\|ZNF300[hs] |
| AMEX60DD005277 | H355_007947[nr]\|AMBRA1[hs] |
| AMEX60DDU001011888 | AMEX60DDU001011888 |
| AMEX60DD013427 | AMEX60DD013427 |
| AMEX60DD014721 | ECM1 |
| AMEX60DDU001003245 | UEVLD[nr]\|LDHB[hs] |
| AMEX60DD046079 | SPON2 |
| AMEX60DD025484 | PLP2 |
| AMEX60DD025541 | AMEX60DD025541 |
| AMEX60DDU001002374 | PIK3R2 |
| AMEX60DD000717 | AMEX60DD000717 |

| | |
|---|---|
| AMEX60DD022495 | THSD7A |
| AMEX60DD013434 | C16H17ORF49[nr]\|C17ORF49[hs] |
| AMEX60DD050967 | MRPL41 |
| AMEX60DDU001033983 | AMEX60DDU001033983 |
| AMEX60DDU001032057 | AMEX60DDU001032057 |
| AMEX60DD014287 | SIRT6[nr] |
| AMEX60DD041508 | FAM214B |
| AMEX60DDU001035789 | LOC108785065[nr] |
| AMEX60DDU001034814 | AMEX60DDU001034814 |
| AMEX60DD049200 | SPART |
| AMEX60DD005102 | APIP[nr] |
| AMEX60DD005280 | HARBI1 |
| AMEX60DD038565 | TDP2 |
| AMEX60DD020993 | ARAF |
| AMEX60DD018021 | LOC102352041[nr]\|GBP1[hs] |
| AMEX60DD023669 | PHYPO_G00144010[nr] |
| AMEX60DD048980 | AMEX60DD048980 |
| AMEX60DDU001001736 | NUDT2[nr] |
| AMEX60DD053757 | ALG9 |
| AMEX60DD017396 | TAF1B[nr] |
| AMEX60DD002326 | LOC103769818[nr]\|KY[hs] |
| AMEX60DD050045 | TPP1.L[nr]\|TPP1[hs] |
| AMEX60DD034472 | SYNDIG1 |
| AMEX60DD014662 | DR999_PMT15143[nr]\|CFAP300[hs] |
| AMEX60DDU001027800 | AMEX60DDU001027800 |
| AMEX60DDU001024227 | AMEX60DDU001024227 |
| AMEX60DD043013 | AMEX60DD043013 |
| AMEX60DDU001029058 | LOC111559199[nr] |
| AMEX60DDU001005051 | VMD2[nr] |
| AMEX60DD022166 | LOC108698892[nr] |
| AMEX60DD001542 | AEBP1 |
| AMEX60DDU001012052 | AMEX60DDU001012052 |
| AMEX60DDU001037919 | AMEX60DDU001037919 |
| AMEX60DD045590 | COMMD8 |
| AMEX60DDU001007671 | AMEX60DDU001007671 |
| AMEX60DD013779 | TLE1.S[nr]\|TLE1[hs] |
| AMEX60DDU001015927 | AMEX60DDU001015927 |
| AMEX60DD041852 | LOC112651661[nr]\|SUB1[hs] |
| AMEX60DD002682 | HS6ST1.L[nr]\|HS6ST1[hs] |
| AMEX60DD042510 | AMEX60DD042510 |
| AMEX60DDU001010432 | AMEX60DDU001010432 |
| AMEX60DD016347 | N/A |
| AMEX60DDU001036610 | AMEX60DDU001036610 |
| AMEX60DDU001028738 | AMEX60DDU001028738 |
| AMEX60DD020766 | MSLN.L[nr]\|MSLN[hs] |

| | |
| --- | --- |
| AMEX60DD031299 | CCDC137 |
| AMEX60DD052781 | LOC115095839[nr]\|COX15[hs] |
| AMEX60DDU001017254 | AMEX60DDU001017254 |
| AMEX60DDU001040790 | AMEX60DDU001040790 |
| AMEX60DDU001007965 | AMEX60DDU001007965 |
| AMEX60DD032592 | KHK |
| AMEX60DD027720 | SH3TC2 |
| AMEX60DD005883 | AMEX60DD005883 |
| AMEX60DD036140 | LOC115082507[nr]\|RAB3GAP2[hs] |
| AMEX60DD049530 | CCDC82 |
| AMEX60DD001040 | LOC106540410[nr]\|RBM19[hs] |
| AMEX60DD047966 | LOC109636691[nr]\|ERVFC1[hs] |
| AMEX60DDU001010817 | AMEX60DDU001010817 |
| AMEX60DD012173 | AMEX60DD012173 |
| AMEX60DD011057 | CDCA4 |
| AMEX60DDU001027966 | LOC106702273[nr] |
| AMEX60DDU001037573 | XELAEV_18000510MG[nr] |
| AMEX60DD028109 | AMEX60DD028109 |
| AMEX60DD022405 | NSUN6[nr] |
| AMEX60DD053168 | NHLRC2 |
| AMEX60DD051298 | FNDC10 |
| AMEX60DD050357 | NCS1 |
| AMEX60DD021757 | CUL2[nr] |
| AMEX60DDU001029477 | LOC106489042[nr]\|BMPER[hs] |
| AMEX60DDU001022604 | AMEX60DDU001022604 |
| AMEX60DD030823 | UBALD2 |
| AMEX60DD041806 | NARS1[hs] |
| AMEX60DD036565 | MEA1 |
| AMEX60DDU001017845 | LOC106578194[nr] |
| AMEX60DDU001038434 | AMEX60DDU001038434 |
| AMEX60DDU001018083 | LOC112546540[nr] |
| AMEX60DD022478 | ARL4A |
| AMEX60DDU001035168 | E1301_TTI003913[nr] |
| AMEX60DDU001011634 | AMEX60DDU001011634 |
| AMEX60DDU001011899 | LOC115088534[nr]\|HARBI1[hs] |
| AMEX60DD012455 | LOC101942174[nr]\|ZNF551[hs] |
| AMEX60DD020607 | TMC7 |
| AMEX60DDU001038701 | AMEX60DDU001038701 |
| AMEX60DD053455 | STT3A |
| AMEX60DD003609 | TRPM7 |
| AMEX60DD013583 | GRIN3B[nr]\|GRIN3A[hs] |
| AMEX60DD034370 | MTRF1L |
| AMEX60DDU001002893 | AMEX60DDU001002893 |
| AMEX60DD030222 | FCHSD1 |
| AMEX60DDU001025246 | AMEX60DDU001025246 |

| | |
|---|---|
| AMEX60DD023916 | LMOD3 |
| AMEX60DD037595 | AMEX60DD037595 |
| AMEX60DD044973 | AMEX60DD044973 |
| AMEX60DD007753 | GAS2L3.L[nr]\|GAS2L3[hs] |
| AMEX60DD012030 | AQR |
| AMEX60DD051511 | AMEX60DD051511 |
| AMEX60DDU001024179 | AMEX60DDU001024179 |
| AMEX60DD003707 | AMEX60DD003707 |
| AMEX60DDU001026697 | AMEX60DDU001026697 |
| AMEX60DD031386 | SLC26A11 |
| AMEX60DD045462 | MTMR7 |
| AMEX60DD036858 | LOC115083636[nr]\|ZNF208[hs] |
| AMEX60DD001212 | TMEM127 |
| AMEX60DDU001015284 | AMEX60DDU001015284 |
| AMEX60DDU001020181 | AMEX60DDU001020181 |
| AMEX60DDU001000631 | LOC108717559[nr] |
| AMEX60DD035164 | TULP4 |
| AMEX60DD018350 | EEF1AKNMT |
| AMEX60DD012485 | AMEX60DD012485 |
| AMEX60DD022666 | AMEX60DD022666 |
| AMEX60DD016422 | NAT14 |
| AMEX60DD020027 | ST3GAL3 |
| AMEX60DD054737 | LOC115097723[nr] |
| AMEX60DDU001003233 | DV515_00002504[nr]\|NADSYN1[hs] |
| AMEX60DD023870 | AMEX60DD023870 |
| AMEX60DDU001034238 | TSC22D2 |
| AMEX60DD039820 | EOD39_11479[nr]\|PDE7A[hs] |
| AMEX60DDU001030797 | LOC112547415[nr] |
| AMEX60DD040040 | AMEX60DD040040 |
| AMEX60DDU001006114 | AMEX60DDU001006114 |
| AMEX60DD022576 | UBA5 |
| AMEX60DDU001041586 | LOC115472519[nr] |
| AMEX60DD005123 | COMMD9 |
| AMEX60DDU001015636 | AMEX60DDU001015636 |
| AMEX60DD017820 | CBFB |
| AMEX60DD003549 | ZWILCH[hs] |
| AMEX60DDU001011812 | PARPI_0009705[nr] |
| AMEX60DD035732 | PLCB1 |
| AMEX60DDU001022048 | ITGB3BP[nr] |
| AMEX60DD013100 | LAMTOR4[nr] |
| AMEX60DDU001001865 | LOC100491442[nr]\|HARBI1[hs] |
| AMEX60DD054853 | LOC108785856[nr] |
| AMEX60DDU001017819 | AMEX60DDU001017819 |
| AMEX60DDU001007530 | AMEX60DDU001007530 |
| AMEX60DD037643 | DACH2 |

| | |
|---|---|
| AMEX60DD025360 | AMEX60DD025360 |
| AMEX60DD052849 | ZDHHC16 |
| AMEX60DDU001034888 | AMEX60DDU001034888 |
| AMEX60DDU001005918 | UY3_16843[nr]\|MTIF2[hs] |
| AMEX60DD009004 | DYRK3 |
| AMEX60DD036099 | KCTD3 |
| AMEX60DD037425 | AMEX60DD037425 |
| AMEX60DD002626 | INPP5D |
| AMEX60DD028357 | MVP |
| AMEX60DD012033 | AMEX60DD012033 |
| AMEX60DD012457 | ZFP982[nr]\|ZNF585B[hs] |
| AMEX60DD048576 | AMEX60DD048576 |
| AMEX60DDU001029852 | AMEX60DDU001029852 |
| AMEX60DD053150 | AMEX60DD053150 |
| AMEX60DDU001004863 | XELAEV_18023478MG[nr] |
| AMEX60DD043673 | LOC112977635[nr] |
| AMEX60DDU001013249 | POL[nr] |
| AMEX60DD001815 | AMEX60DD001815 |
| AMEX60DD039088 | LOC104635011[nr]\|ATP9B[hs] |
| AMEX60DD047840 | NMS |
| AMEX60DD054732 | ULK2 |
| AMEX60DD022140 | AMEX60DD022140 |
| AMEX60DD018969 | ZZZ3 |
| AMEX60DDU001021997 | IL11RA |
| AMEX60DDU001041913 | AMEX60DDU001041913 |
| AMEX60DD001710 | AB205_0043540[nr]\|LSG1[hs] |
| AMEX60DD048443 | AMEX60DD048443 |
| AMEX60DD056682 | AMEX60DD056682 |
| AMEX60DD056796 | AMEX60DD056796 |
| AMEX60DDU001004748 | AMEX60DDU001004748 |
| AMEX60DD028421 | LOC115094236[nr]\|EIF3C[hs] |
| AMEX60DD001282 | LOC115092869[nr]\|PSD4[hs] |
| AMEX60DDU001031734 | AMEX60DDU001031734 |
| AMEX60DDU001020992 | AMEX60DDU001020992 |
| AMEX60DDU001002496 | PLPPR5 |
| AMEX60DD026635 | LOC101934670[nr] |
| AMEX60DD041810 | ND5 |
| AMEX60DD026953 | LOC104558801[nr]\|SLCO4A1[hs] |
| AMEX60DD022251 | VPS50 |
| AMEX60DDU001025712 | LOC115080967[nr] |
| AMEX60DDU001037389 | AMEX60DDU001037389 |
| AMEX60DD028297 | TRIM72 |
| AMEX60DDU001005029 | AMEX60DDU001005029 |
| AMEX60DD016295 | LOC108792101[nr]\|PACSIN3[hs] |
| AMEX60DDU001003445 | AMEX60DDU001003445 |

| | |
| --- | --- |
| AMEX60DDU001006121 | AMEX60DDU001006121 |
| AMEX60DD048218 | LOC115469055[nr]\|BHMT[hs] |
| AMEX60DDU001004293 | LOC109951735[nr] |
| AMEX60DDU001040150 | AMEX60DDU001040150 |
| AMEX60DD011230 | EML5 |
| AMEX60DDU001020476 | AMEX60DDU001020476 |
| AMEX60DD052218 | POLR3A |
| AMEX60DDU001040994 | AMEX60DDU001040994 |
| AMEX60DDU001029669 | AMEX60DDU001029669 |
| AMEX60DD056109 | EAF2 |
| AMEX60DD027047 | TCEA2 |
| AMEX60DDU001034632 | AMEX60DDU001034632 |
| AMEX60DDU001026821 | AMEX60DDU001026821 |
| AMEX60DD050255 | CDK9 |
| AMEX60DDU001001640 | AMEX60DDU001001640 |
| AMEX60DD002397 | CDK20 |
| AMEX60DD033791 | AMEX60DD033791 |
| AMEX60DD038183 | LZTFL1 |
| AMEX60DD047161 | PCP4 |
| AMEX60DD027408 | ATP9A |
| AMEX60DD044041 | UNC5C |
| AMEX60DDU001002586 | AMEX60DDU001002586 |
| AMEX60DD011797 | AMEX60DD011797 |
| AMEX60DDU001018467 | LOC116219098[nr] |
| AMEX60DD029943 | LOC108790506[nr] |
| AMEX60DD012398 | LOC104058473[nr] |
| AMEX60DD045069 | E1301_TTI022802[nr]\|TRIM2[hs] |
| AMEX60DD051615 | LOC115088534[nr]\|HARBI1[hs] |
| AMEX60DDU001034217 | AMEX60DDU001034217 |
| AMEX60DD006330 | CTTNBP2[nr]\|KIAA1758[hs] |
| AMEX60DD008059 | SLC35B4 |
| AMEX60DD038065 | AMEX60DD038065 |
| AMEX60DD002419 | AMEX60DD002419 |
| AMEX60DD036702 | LOC113935897[nr]\|LOC90346[hs] |
| AMEX60DD019363 | RAVER2 |
| AMEX60DDU001040705 | LOC114645567[nr] |
| AMEX60DDU001034498 | AMEX60DDU001034498 |
| AMEX60DD005894 | AMEX60DD005894 |
| AMEX60DD040722 | AMEX60DD040722 |
| AMEX60DD027593 | ZMYND8 |
| AMEX60DD014175 | RAB8A[nr] |
| AMEX60DD037021 | AMEX60DD037021 |
| AMEX60DD023342 | IP6K2 |
| AMEX60DD014784 | IFIH1 |
| AMEX60DD049637 | PRSS23 |

| | |
| --- | --- |
| AMEX60DDU001032706 | AMEX60DDU001032706 |
| AMEX60DD005626 | KDF1 |
| AMEX60DDU001025514 | AMEX60DDU001025514 |
| AMEX60DD005972 | DLGAP3 |
| AMEX60DD034560 | AMEX60DD034560 |
| AMEX60DDU001035944 | AMEX60DDU001035944 |
| AMEX60DD015880 | LOC110086504[nr] |
| AMEX60DD030862 | ITGB4 |
| AMEX60DD026696 | LOC115388170[nr]\|KLRF1[hs] |
| AMEX60DDU001042264 | LOC112545447[nr] |
| AMEX60DDU001041021 | AMEX60DDU001041021 |
| AMEX60DD031330 | TEPSIN |
| AMEX60DD037382 | RADX |
| AMEX60DD049105 | LOC100964149[nr]\|VWA8[hs] |
| AMEX60DD003505 | FAM169B[nr]\|FAM169A[hs] |
| AMEX60DD040528 | KCNQ3 |
| AMEX60DD018999 | ODF2L |
| AMEX60DD045013 | AMEX60DD045013 |
| AMEX60DD037622 | AMEX60DD037622 |
| AMEX60DD000171 | PGAM5 |
| AMEX60DDU001034546 | AMEX60DDU001034546 |
| AMEX60DDU001017365 | XELAEV_18026406MG[nr] |
| AMEX60DD010070 | CNP |
| AMEX60DD025137 | RIN1[nr]\|RIN2[hs] |
| AMEX60DD009746 | MARCHF10 |
| AMEX60DDU001032728 | AMEX60DDU001032728 |
| AMEX60DD009790 | LOC108803875[nr]\|BECN1[hs] |
| AMEX60DD015307 | DNTS_000280[nr]\|SLC25A5[hs] |
| AMEX60DDU001000844 | LOC115096784[nr]\|PIEZO2[hs] |
| AMEX60DD009869 | AMEX60DD009869 |
| AMEX60DDU001002437 | MBLAC1 |
| AMEX60DD012279 | AMEX60DD012279 |
| AMEX60DDU001014871 | ROHU_016695[nr]\|HARBI1[hs] |
| AMEX60DDU001012583 | AMEX60DDU001012583 |
| AMEX60DD034353 | PDE7B |
| AMEX60DDU001001935 | AMEX60DDU001001935 |
| AMEX60DD029257 | CBX7 |
| AMEX60DDU001027117 | AMEX60DDU001027117 |
| AMEX60DD001206 | AMEX60DD001206 |
| AMEX60DDU001037939 | AMEX60DDU001037939 |
| AMEX60DD015099 | CIART |
| AMEX60DD030398 | AMEX60DD030398 |
| AMEX60DD030401 | AMEX60DD030401 |
| AMEX60DD052717 | AMEX60DD052717 |
| AMEX60DD038035 | NPSR1 |

| | |
| --- | --- |
| AMEX60DDU001040166 | SLTM[nr] |
| AMEX60DDU001008653 | AMEX60DDU001008653 |
| AMEX60DDU001000080 | AMEX60DDU001000080 |
| AMEX60DD041860 | ADAMTS12 |
| AMEX60DD039579 | CDH2 |
| AMEX60DDU001003518 | AMEX60DDU001003518 |
| AMEX60DD024895 | EML2 |
| AMEX60DD000261 | AMEX60DD000261 |
| AMEX60DD002214 | AMEX60DD002214 |
| AMEX60DD040785 | AMEX60DD040785 |
| AMEX60DDU001008866 | AMEX60DDU001008866 |
| AMEX60DDU001015228 | AMEX60DDU001015228 |
| AMEX60DDU001001356 | LOC109200410[nr]\|LOC105373926[hs] |
| AMEX60DD039089 | ATP9B |
| AMEX60DDU001029064 | AMEX60DDU001029064 |
| AMEX60DD014944 | SNX27 |
| AMEX60DD000757 | ACACB |
| AMEX60DD017470 | CIBAR2 |
| AMEX60DD045161 | RXFP1.L[nr]\|RXFP1[hs] |
| AMEX60DD033444 | LOC115610141[nr]\|GSTA4[hs] |
| AMEX60DDU001039772 | LOC106702273[nr]\|ENV[hs] |
| AMEX60DD031178 | AMZ2 |
| AMEX60DDU001017224 | AMEX60DDU001017224 |
| AMEX60DD005630 | LOC115100567[nr]\|UMOD[hs] |
| AMEX60DDU001017984 | IP6K3[nr] |
| AMEX60DDU001014726 | AMEX60DDU001014726 |
| AMEX60DD010734 | DXO |
| AMEX60DDU001025627 | LOC108718530[nr]\|ERV3-2[hs] |
| AMEX60DD008789 | TULP1 |
| AMEX60DDU001022413 | AMEX60DDU001022413 |
| AMEX60DD010525 | C2 |
| AMEX60DD025097 | BAD |
| AMEX60DD016640 | LOC108697799[nr] |
| AMEX60DD000431 | LLAP_20936[nr]\|GGT5[hs] |
| AMEX60DDU001030440 | AMEX60DDU001030440 |
| AMEX60DD039135 | NETO1 |
| AMEX60DDU001009469 | AMEX60DDU001009469 |
| AMEX60DDU001003166 | AMEX60DDU001003166 |
| AMEX60DD004161 | FANCI[nr] |
| AMEX60DDU001010731 | AMEX60DDU001010731 |
| AMEX60DD003548 | RPL4 |
| AMEX60DD005604 | AMEX60DD005604 |
| AMEX60DD039822 | DPX16_23792[nr] |
| AMEX60DD032817 | MTMR9 |
| AMEX60DDU001034365 | AMEX60DDU001034365 |

| | |
|---|---|
| AMEX60DDU001039903 | PLEKHA4[nr] |
| AMEX60DD033179 | AMEX60DD033179 |
| AMEX60DD052312 | AMEX60DD052312 |
| AMEX60DDU001025779 | AMEX60DDU001025779 |
| AMEX60DD028726 | ATP6V0E1 |
| AMEX60DDU001003827 | XELAEV_18012125MG[nr] |
| AMEX60DD053521 | AMEX60DD053521 |
| AMEX60DDU001034537 | LOC115381268[nr] |
| AMEX60DDU001014823 | AMEX60DDU001014823 |
| AMEX60DD020186 | AMEX60DD020186 |
| AMEX60DDU001030975 | LOC106555206[nr] |
| AMEX60DD045636 | LOC105293881[nr]\|LIMCH1[hs] |
| AMEX60DD024945 | AMEX60DD024945 |
| AMEX60DDU001007526 | AMEX60DDU001007526 |
| AMEX60DD046462 | PRDM9 |
| AMEX60DD054952 | YWHAE |
| AMEX60DDU001015238 | LOC116219103[nr] |
| AMEX60DDU001000598 | AMEX60DDU001000598 |
| AMEX60DDU001004502 | DPX16_9931[nr] |
| AMEX60DDU001016740 | LOC115472484[nr] |
| AMEX60DD032387 | DR999_PMT20382[nr]\|NLRP12[hs] |
| AMEX60DDU001041679 | AMEX60DDU001041679 |
| AMEX60DDU001015776 | AMEX60DDU001015776 |
| AMEX60DD022416 | PLXDC2[nr] |
| AMEX60DD018823 | AMEX60DD018823 |
| AMEX60DD052963 | MFSD13A |
| AMEX60DDU001017477 | LOC115088521[nr] |
| AMEX60DDU001012787 | AMEX60DDU001012787 |
| AMEX60DDU001035371 | AMEX60DDU001035371 |
| AMEX60DD045967 | HMX1 |
| AMEX60DD031903 | ICAM5 |
| AMEX60DDU001022435 | AMEX60DDU001022435 |
| AMEX60DD003634 | APBA2 |
| AMEX60DD036494 | LOC102456152[nr]\|EPHX1[hs] |
| AMEX60DD052554 | PCGF5 |
| AMEX60DDU001039409 | UNC5D[nr] |
| AMEX60DD011296 | PRRC2A |
| AMEX60DDU001020944 | AMEX60DDU001020944 |
| AMEX60DDU001022822 | AMEX60DDU001022822 |
| AMEX60DD005327 | AMEX60DD005327 |
| AMEX60DD013010 | AMEX60DD013010 |
| AMEX60DDU001014686 | AMEX60DDU001014686 |
| AMEX60DD043331 | UHRF2 |
| AMEX60DD026767 | LOC108696957[nr] |
| AMEX60DDU001028792 | AMEX60DDU001028792 |

| | |
|---|---|
| AMEX60DD048583 | CLCN4[hs] |
| AMEX60DDU001025390 | AMEX60DDU001025390 |
| AMEX60DD025037 | DRAP1 |
| AMEX60DD023083 | AMEX60DD023083 |
| AMEX60DDU001002649 | LOC108802456[nr] |
| AMEX60DD025381 | LRRN4CL |
| AMEX60DDU001021962 | AMEX60DDU001021962 |
| AMEX60DD041991 | SELENOP |
| AMEX60DD056135 | EPB41L5 |
| AMEX60DDU001035736 | LOC110538723[nr]\|ENV[hs] |
| AMEX60DD003753 | DUT |
| AMEX60DDU001004885 | CIB84_008160[nr]\|USP45[hs] |
| AMEX60DD031978 | LOC115480394[nr] |
| AMEX60DD009718 | CCDC47 |
| AMEX60DD056040 | CEP70 |
| AMEX60DD038370 | EXOC2 |
| AMEX60DD024058 | ZBTB11 |
| AMEX60DDU001006929 | AMEX60DDU001006929 |
| AMEX60DDU001009769 | AMEX60DDU001009769 |
| AMEX60DD025671 | GSONMT00001794001[nr] |
| AMEX60DD022492 | TMEM106B |
| AMEX60DDU001006790 | AMEX60DDU001006790 |
| AMEX60DD054293 | LOC115097197[nr]\|EPX[hs] |
| AMEX60DD017988 | LOC115475764[nr]\|ZNF845[hs] |
| AMEX60DDU001017444 | PODXL2[nr] |
| AMEX60DD047029 | B4GALT4 |
| AMEX60DD025487 | AMEX60DD025487 |
| AMEX60DD043243 | HNRNPK |
| AMEX60DD052733 | MKI67.S[nr] |
| AMEX60DD002053 | U2SURP |
| AMEX60DDU001006619 | AMEX60DDU001006619 |
| AMEX60DD036710 | PRDM9 |
| AMEX60DD026929 | OSBPL2 |
| AMEX60DD035901 | MSH6 |
| AMEX60DDU001011536 | LOC103281815[nr]\|RTL1[hs] |
| AMEX60DD037256 | LOC103168222[nr]\|CRACDL[hs] |
| AMEX60DD036564 | LOC103617489[nr]\|KLHDC3[hs] |
| AMEX60DDU001009014 | LOC115388170[nr] |
| AMEX60DD013464 | GNG7 |
| AMEX60DDU001040273 | AMEX60DDU001040273 |
| AMEX60DD018202 | LOC112107405[nr]\|RC3H1[hs] |
| AMEX60DD030701 | NDEL1 |
| AMEX60DDU001037947 | LOC106702273[nr]\|ENV[hs] |
| AMEX60DD028590 | GGT7 |
| AMEX60DDU001026761 | AMEX60DDU001026761 |

| | |
|---|---|
| AMEX60DD038253 | AMEX60DD038253 |
| AMEX60DD049157 | LHFPL6 |
| AMEX60DDU001017235 | AMEX60DDU001017235 |
| AMEX60DD013004 | LOC102359238[nr]\|VCX3B[hs] |
| AMEX60DD052118 | LOC101941448[nr] |
| AMEX60DDU001017019 | LOC102461666[nr] |
| AMEX60DDU001013323 | AMEX60DDU001013323 |
| AMEX60DD008353 | UTP20 |
| AMEX60DD019577 | MAGOH[nr]\|MAGOHB[hs] |
| AMEX60DDU001027539 | AMEX60DDU001027539 |
| AMEX60DD016506 | LOC108789537[nr]\|GSG1L[hs] |
| AMEX60DDU001025146 | AMEX60DDU001025146 |
| AMEX60DD028862 | RAD50 |
| AMEX60DD024042 | IQSEC1 |
| AMEX60DDU001007434 | AMEX60DDU001007434 |
| AMEX60DDU001014910 | AMEX60DDU001014910 |
| AMEX60DDU001019979 | LOC115371064[nr] |
| AMEX60DD031088 | AMEX60DD031088 |
| AMEX60DD036135 | SLC30A10 |
| AMEX60DDU001029526 | AMEX60DDU001029526 |
| AMEX60DD010859 | MHC[nr]\|HLA-C[hs] |
| AMEX60DDU001023429 | AMEX60DDU001023429 |
| AMEX60DD003521 | LOC115075336[nr]\|CERS2[hs] |
| AMEX60DDU001038838 | AMEX60DDU001038838 |
| AMEX60DDU001041636 | AMEX60DDU001041636 |
| AMEX60DD011482 | YLPM1 |
| AMEX60DD046511 | MOGS |
| AMEX60DD013502 | AMEX60DD013502 |
| AMEX60DDU001039689 | AMEX60DDU001039689 |
| AMEX60DD055305 | INTEGRIN[nr]\|ITGAV[hs] |
| AMEX60DD025052 | KAT5 |
| AMEX60DD033958 | LOC102443612[nr] |
| AMEX60DD051597 | LOC115395558[nr] |
| AMEX60DDU001024714 | AMEX60DDU001024714 |
| AMEX60DDU001038873 | AMEX60DDU001038873 |
| AMEX60DD036122 | RRP15[nr] |
| AMEX60DD007891 | LOC114595149[nr] |
| AMEX60DDU001028592 | AMEX60DDU001028592 |
| AMEX60DDU001033461 | AMEX60DDU001033461 |
| AMEX60DD010537 | LOC115081434[nr]\|CRAT[hs] |
| AMEX60DD040929 | ZNF432[nr]\|ZNF268[hs] |
| AMEX60DDU001007551 | AMEX60DDU001007551 |
| AMEX60DD044086 | AMEX60DD044086 |
| AMEX60DD020838 | LOC102461666[nr] |
| AMEX60DD005388 | AMEX60DD005388 |

| | |
|---|---|
| AMEX60DD019696 | TRABD2B |
| AMEX60DD054841 | TRAF4 |
| AMEX60DD015528 | VAC14 |
| AMEX60DD048481 | SMPX |
| AMEX60DDU001028217 | AMEX60DDU001028217 |
| AMEX60DD009479 | LOC102352485[nr]\|C14ORF119[hs] |
| AMEX60DDU001032058 | AMEX60DDU001032058 |
| AMEX60DDU001029979 | AMEX60DDU001029979 |
| AMEX60DD024864 | PPP1R13L |
| AMEX60DD041794 | CCDC68 |
| AMEX60DDU001006711 | AMEX60DDU001006711 |
| AMEX60DD016992 | LOC104151922[nr]\|ZFHX3[hs] |
| AMEX60DDU001035171 | PARPI_0004082[nr] |
| AMEX60DDU001029069 | AMEX60DDU001029069 |
| AMEX60DD033853 | LOC114467934[nr] |
| AMEX60DD013612 | LOC115478329[nr] |
| AMEX60DD007939 | AMEX60DD007939 |
| AMEX60DD055730 | TTC21B |
| AMEX60DD016231 | WDR3[nr]\|LOC100130764[hs] |
| AMEX60DDU001041044 | AMEX60DDU001041044 |
| AMEX60DD052743 | DOCK1 |
| AMEX60DD018655 | IER5.L[nr]\|IER5[hs] |
| AMEX60DDU001014743 | AMEX60DDU001014743 |
| AMEX60DDU001022902 | AMEX60DDU001022902 |
| AMEX60DD024247 | TERF2IP[nr] |
| AMEX60DD047344 | AMEX60DD047344 |
| AMEX60DD013035 | LOC109085450[nr] |
| AMEX60DDU001038092 | AMEX60DDU001038092 |
| AMEX60DD045054 | FBXW7 |
| AMEX60DD003016 | AMEX60DD003016 |
| AMEX60DD023198 | PLXNB1 |
| AMEX60DD050121 | AMEX60DD050121 |
| AMEX60DDU001033378 | AMEX60DDU001033378 |
| AMEX60DDU001008428 | LOC106731654[nr] |
| AMEX60DD037946 | LOC113138288[nr] |
| AMEX60DD014752 | LOC111194348[nr] |
| AMEX60DDU001023920 | AMEX60DDU001023920 |
| AMEX60DDU001007773 | AMEX60DDU001007773 |
| AMEX60DD036121 | AMEX60DD036121 |
| AMEX60DDU001027212 | ITGB3BP[nr] |
| AMEX60DD000274 | N/A |
| AMEX60DDU001016795 | LOC114430284[nr] |
| AMEX60DDU001002837 | LOC115396492[nr] |
| AMEX60DDU001035310 | LOC108785065[nr] |
| AMEX60DD055877 | KIF5C |

| | |
| --- | --- |
| AMEX60DD001383 | STAMBP |
| AMEX60DDU001034452 | AMEX60DDU001034452 |
| AMEX60DDU001006067 | AMEX60DDU001006067 |
| AMEX60DD010876 | AMEX60DD010876 |
| AMEX60DD035167 | DYNLT1 |
| AMEX60DD046433 | ZFP993[nr] |
| AMEX60DD004662 | UEVLD |
| AMEX60DDU001010330 | AMEX60DDU001010330 |
| AMEX60DDU001029039 | AMEX60DDU001029039 |
| AMEX60DD019947 | AMEX60DD019947 |
| AMEX60DD001715 | FAM43A |
| AMEX60DD025655 | KCND1 |
| AMEX60DD056171 | LOC104478078[nr]\|CNTNAP5[hs] |
| AMEX60DD017591 | THAP7.S[nr]\|THAP7[hs] |
| AMEX60DDU001041644 | AMEX60DDU001041644 |
| AMEX60DD007886 | CHKB |
| AMEX60DD003228 | PLAAT1 |
| AMEX60DDU001015268 | SYN2[nr] |
| AMEX60DD015807 | LOC115094265[nr]\|ZNF345[hs] |
| AMEX60DD048393 | ZFX |
| AMEX60DDU001041899 | AMEX60DDU001041899 |
| AMEX60DDU001026683 | LOC106573759[nr] |
| AMEX60DD056078 | KALRN |
| AMEX60DD046363 | LOC108803380[nr]\|ZNF605[hs] |
| AMEX60DD044173 | ADAMTS3 |
| AMEX60DDU001022812 | AMEX60DDU001022812 |
| AMEX60DDU001005382 | LOC115469003[nr]\|HARBI1[hs] |
| AMEX60DD025446 | LOC101609297[nr]\|SMC1A[hs] |
| AMEX60DDU001040002 | LOC110367566[nr] |
| AMEX60DD029051 | PURA |
| AMEX60DDU001039498 | AMEX60DDU001039498 |
| AMEX60DDU001036109 | AMEX60DDU001036109 |
| AMEX60DD041937 | LIFR |
| AMEX60DD056797 | LOC115094349[nr] |
| AMEX60DD041583 | AMEX60DD041583 |
| AMEX60DDU001031578 | AMEX60DDU001031578 |
| AMEX60DD037515 | WDR44 |
| AMEX60DD008788 | TEAD3[nr] |
| AMEX60DD024982 | RBM4B |
| AMEX60DDU001003512 | XELAEV_18005457MG[nr] |
| AMEX60DD025858 | USP42 |
| AMEX60DD027620 | FITM2 |
| AMEX60DD007221 | DTX4 |
| AMEX60DD055862 | N/A |
| AMEX60DD021035 | CXXC1 |

| | |
|---|---|
| AMEX60DD019089 | DR999_PMT11693[nr]\|LRRC8D[hs] |
| AMEX60DD029422 | LOC103174499[nr]\|TRIM27[hs] |
| AMEX60DD048628 | LOC115092469[nr]\|HS6ST3[hs] |
| AMEX60DDU001004943 | AMEX60DDU001004943 |
| AMEX60DD025621 | TMEM187 |
| AMEX60DD017330 | TSEN34.L[nr]\|TSEN34[hs] |
| AMEX60DD047481 | AMEX60DD047481 |
| AMEX60DD015677 | AMEX60DD015677 |
| AMEX60DD054028 | TMEM218 |
| AMEX60DD041771 | DCC |
| AMEX60DD056663 | AMEX60DD056663 |
| AMEX60DD032865 | AMEX60DD032865 |
| AMEX60DDU001019131 | LOC109047699[nr]\|HARBI1[hs] |
| AMEX60DDU001028225 | AMEX60DDU001028225 |
| AMEX60DD056499 | LOC114789635[nr] |
| AMEX60DD030133 | LOC115079863[nr]\|TCOF1[hs] |
| AMEX60DD012436 | AMEX60DD012436 |
| AMEX60DD050941 | AMEX60DD050941 |
| AMEX60DDU001008484 | AMEX60DDU001008484 |
| AMEX60DD030512 | DDX47 |
| AMEX60DD001390 | FAM136A |
| AMEX60DD039081 | SLC66A2 |
| AMEX60DDU001018909 | AMEX60DDU001018909 |
| AMEX60DD028221 | LOC112115274[nr]\|ART5[hs] |
| AMEX60DDU001037177 | AMEX60DDU001037177 |
| AMEX60DDU001026406 | AMEX60DDU001026406 |
| AMEX60DDU001033202 | LOC112543511[nr] |
| AMEX60DD025992 | TMEM11[nr]\|ENO1[hs] |
| AMEX60DD036515 | HSP90AB1[nr] |
| AMEX60DD034659 | AMEX60DD034659 |
| AMEX60DD051997 | PARG[nr]\|LOC727726[hs] |
| AMEX60DD030887 | AMEX60DD030887 |
| AMEX60DDU001007207 | LOC112547415[nr] |
| AMEX60DD015009 | CHTOP |
| AMEX60DDU001025122 | AMEX60DDU001025122 |
| AMEX60DD034491 | ENTPD6 |
| AMEX60DD041815 | AMEX60DD041815 |
| AMEX60DDU001020808 | AMEX60DDU001020808 |
| AMEX60DD024523 | AMEX60DD024523 |
| AMEX60DD003783 | LARP6 |
| AMEX60DD025230 | AMEX60DD025230 |
| AMEX60DDU001041741 | AMEX60DDU001041741 |
| AMEX60DDU001002924 | LOC114595149[nr] |
| AMEX60DDU001007325 | AMEX60DDU001007325 |
| AMEX60DD008926 | RAP1B[hs] |

| | |
|---|---|
| AMEX60DD042398 | LOC104924344[nr]\|HEXB[hs] |
| AMEX60DD025863 | AIMP2 |
| AMEX60DDU001019692 | AMEX60DDU001019692 |
| AMEX60DDU001014641 | LOC115361035[nr] |
| AMEX60DD023439 | AMEX60DD023439 |
| AMEX60DD056198 | TMEM169 |
| AMEX60DDU001002790 | LOC104044591[nr]\|KDM4B[hs] |
| AMEX60DDU001019503 | AMEX60DDU001019503 |
| AMEX60DD035644 | EHBP1 |
| AMEX60DD040727 | DR999_PMT20180[nr]\|CYHR1[hs] |
| AMEX60DD027209 | POFUT1 |
| AMEX60DD036244 | EHD3 |
| AMEX60DDU001006390 | AMEX60DDU001006390 |
| AMEX60DDU001019525 | AMEX60DDU001019525 |
| AMEX60DDU001019950 | LOC113746826[nr] |
| AMEX60DD047679 | LOC113837993[nr] |
| AMEX60DD022225 | GATAD1 |
| AMEX60DD045059 | AMEX60DD045059 |
| AMEX60DD013789 | TLE5[hs] |
| AMEX60DD027632 | PKIG |
| AMEX60DDU001000233 | AMEX60DDU001000233 |
| AMEX60DDU001018288 | LOC115084588[nr] |
| AMEX60DD001657 | LAMP3[nr] |
| AMEX60DD051338 | AMEX60DD051338 |
| AMEX60DD046747 | NHLH2 |
| AMEX60DDU001025056 | ORF2P[nr] |
| AMEX60DD047707 | FAM155A[nr] |
| AMEX60DDU001007953 | AMEX60DDU001007953 |
| AMEX60DD010213 | PARPI_0000788[nr]\|LRRC46[hs] |
| AMEX60DD004012 | TLN2 |
| AMEX60DD016103 | ROHU_007131[nr] |
| AMEX60DD038819 | AMEX60DD038819 |
| AMEX60DDU001010169 | AMEX60DDU001010169 |
| AMEX60DDU001008357 | AMEX60DDU001008357 |
| AMEX60DDU001019566 | VMD2[nr] |
| AMEX60DD054296 | TMEM248 |
| AMEX60DD056342 | DES |
| AMEX60DD000469 | FD755_009355[nr]\|LOC340211[hs] |
| AMEX60DD029891 | MCRS1 |
| AMEX60DD006637 | AMEX60DD006637 |
| AMEX60DDU001027766 | AMEX60DDU001027766 |
| AMEX60DDU001031008 | AMEX60DDU001031008 |
| AMEX60DDU001022151 | AMEX60DDU001022151 |
| AMEX60DD035437 | AMEX60DD035437 |
| AMEX60DDU001033488 | LOC106733090[nr] |

| | |
|---|---|
| AMEX60DD052318 | IFFO2 |
| AMEX60DD027206 | TM9SF4 |
| AMEX60DD007861 | LOC114595149[nr] |
| AMEX60DD023201 | CCDC51 |
| AMEX60DDU001029651 | AMEX60DDU001029651 |
| AMEX60DDU001025083 | AMEX60DDU001025083 |
| AMEX60DDU001014476 | AMEX60DDU001014476 |
| AMEX60DD043658 | SLC4A4 |
| AMEX60DD045898 | JAKMIP1 |
| AMEX60DD010371 | LOC115082302[nr]\|TRIM39[hs] |
| AMEX60DDU001029150 | AMEX60DDU001029150 |
| AMEX60DDU001020567 | ORF2P[nr] |
| AMEX60DD025976 | MPRIP |
| AMEX60DD009992 | LOC114668437[nr] |
| AMEX60DD018769 | PTBP2 |
| AMEX60DDU001002623 | AMEX60DDU001002623 |
| AMEX60DD039410 | ARPC3.L[nr]\|ARPC3[hs] |
| AMEX60DDU001002626 | AMEX60DDU001002626.1 |
| AMEX60DD043221 | AMEX60DD043221 |
| AMEX60DD003305 | LOC115478996[nr] |
| AMEX60DD027678 | NCOA5[nr] |
| AMEX60DD000066 | AMEX60DD000066 |
| AMEX60DDU001020074 | AMEX60DDU001020074 |
| AMEX60DD030454 | UY3_09712[nr]\|FOXRED2[hs] |
| AMEX60DDU001016976 | AMEX60DDU001016976 |
| AMEX60DD016343 | FTH1[hs] |
| AMEX60DDU001031736 | AMEX60DDU001031736 |
| AMEX60DD019542 | AMEX60DD019542 |
| AMEX60DD045017 | AMEX60DD045017 |
| AMEX60DDU001020171 | AMEX60DDU001020171 |
| AMEX60DDU001024971 | AMEX60DDU001024971 |
| AMEX60DDU001041795 | AMEX60DDU001041795 |
| AMEX60DD009657 | PLEKHM1 |
| AMEX60DDU001028680 | AMEX60DDU001028680 |
| AMEX60DDU001004623 | AMEX60DDU001004623 |
| AMEX60DD037207 | GRIA3[nr] |
| AMEX60DD035440 | PNPT1 |
| AMEX60DDU001006859 | AMEX60DDU001006859 |
| AMEX60DDU001017855 | LOC108698892[nr]\|ERV3-2[hs] |
| AMEX60DD053495 | GRAMD1B |
| AMEX60DDU001024696 | AMEX60DDU001024696 |
| AMEX60DD022824 | CHN2 |
| AMEX60DD039399 | FAM210A |
| AMEX60DD015827 | HEATR3 |
| AMEX60DDU001027099 | AMEX60DDU001027099 |

| | |
| --- | --- |
| AMEX60DD035754 | AAES_163428[nr]\|HSD17B6[hs] |
| AMEX60DDU001039652 | AMEX60DDU001039652 |
| AMEX60DD029433 | AMEX60DD029433 |
| AMEX60DD055465 | COPS8 |
| AMEX60DDU001018291 | AMEX60DDU001018291 |
| AMEX60DD051749 | PIK3AP1 |
| AMEX60DD013097 | MAP11 |
| AMEX60DD021590 | PAXIP1 |
| AMEX60DD037445 | LOC115371027[nr] |
| AMEX60DD013692 | AMEX60DD013692 |
| AMEX60DDU001018785 | AMEX60DDU001018785 |
| AMEX60DDU001037928 | AMEX60DDU001037928 |
| AMEX60DDU001009006 | AMEX60DDU001009006 |
| AMEX60DDU001029400 | PARPI_0029192[nr] |
| AMEX60DD027700 | LOC115088534[nr] |
| AMEX60DDU001030212 | AMEX60DDU001030212 |
| AMEX60DD027279 | STX16 |
| AMEX60DD024348 | VMD2[nr] |
| AMEX60DD036173 | DISP1 |
| AMEX60DD026007 | LOC115075658[nr] |
| AMEX60DDU001005726 | AMEX60DDU001005726 |
| AMEX60DD026050 | AMEX60DD026050 |
| AMEX60DDU001029569 | ACOXL |
| AMEX60DD051834 | CAMK2G[hs] |
| AMEX60DDU001012429 | AMEX60DDU001012429 |
| AMEX60DD003568 | SH3GL3 |
| AMEX60DD033019 | SF3B6 |
| AMEX60DDU001023726 | AMEX60DDU001023726 |
| AMEX60DDU001006510 | AMEX60DDU001006510 |
| AMEX60DD036572 | PEX6 |
| AMEX60DD040546 | TG |
| AMEX60DD029082 | RRP7A |
| AMEX60DD015796 | LOC101944996[nr]\|ZFP3[hs] |
| AMEX60DDU001014776 | AMEX60DDU001014776 |
| AMEX60DD014166 | COMP |
| AMEX60DD052553 | AMEX60DD052553 |
| AMEX60DDU001007719 | ASZ78_004240[nr]\|HMGCR[hs] |
| AMEX60DDU001004994 | NUP85[hs] |
| AMEX60DDU001036091 | AMEX60DDU001036091 |
| AMEX60DD011538 | LOC115477891[nr]\|PAK6[hs] |
| AMEX60DDU001008796 | AMEX60DDU001008796 |
| AMEX60DDU001027691 | LOC113651754[nr] |
| AMEX60DD046170 | LRRTM1 |
| AMEX60DD006297 | BMT2 |
| AMEX60DD051402 | AMEX60DD051402 |

| | |
| --- | --- |
| AMEX60DD017323 | LOC100485009[nr]\|NPTX1[hs] |
| AMEX60DDU001028560 | PDE4C.S[nr] |
| AMEX60DD006079 | AMEX60DD006079 |
| AMEX60DDU001025312 | AMEX60DDU001025312 |
| AMEX60DDU001013671 | AMEX60DDU001013671 |
| AMEX60DD001275 | LOC115469246[nr] |
| AMEX60DD037308 | MTMR1 |
| AMEX60DD052861 | ARHGAP19 |
| AMEX60DDU001013641 | AMEX60DDU001013641 |
| AMEX60DDU001004694 | AMEX60DDU001004694 |
| AMEX60DD050125 | LOC102932778[nr]\|ZNF420[hs] |
| AMEX60DD045383 | AMEX60DD045383 |
| AMEX60DDU001018421 | LOC115481447[nr]\|PARP10[hs] |
| AMEX60DDU001031061 | AMEX60DDU001031061 |
| AMEX60DDU001007109 | AMEX60DDU001007109 |
| AMEX60DDU001008562 | LOC113094960[nr] |
| AMEX60DDU001030433 | AMEX60DDU001030433 |
| AMEX60DDU001036599 | DPX16_21124[nr]\|NAG13[hs] |
| AMEX60DDU001005687 | AMEX60DDU001005687 |
| AMEX60DD046671 | LOC105893613[nr] |
| AMEX60DD013030 | AMEX60DD013030 |
| AMEX60DDU001016208 | LOC115370421[nr] |
| AMEX60DD000333 | LOC102461666[nr] |
| AMEX60DD005930 | LOC102461666[nr] |
| AMEX60DDU001039761 | AMEX60DDU001039761 |
| AMEX60DD047318 | AMEX60DD047318 |
| AMEX60DD042908 | MARCHF3 |
| AMEX60DD042466 | AK6[nr] |
| AMEX60DD012829 | AMEX60DD012829 |
| AMEX60DDU001009342 | AMEX60DDU001009342 |
| AMEX60DD027844 | AMEX60DD027844 |
| AMEX60DD031261 | CDC42EP4 |
| AMEX60DD000450 | BCR |
| AMEX60DD054674 | TRIM37 |
| AMEX60DD026532 | LOC115078466[nr] |
| AMEX60DD009333 | REM2 |
| AMEX60DD027230 | PPP1R3D |
| AMEX60DD048459 | NIT2 |
| AMEX60DD002884 | GAS6 |
| AMEX60DD022268 | LOC115468671[nr]\|TFPI2[hs] |
| AMEX60DDU001008625 | AMEX60DDU001008625 |
| AMEX60DD007295 | KDM2A |
| AMEX60DDU001038648 | AMEX60DDU001038648 |
| AMEX60DDU001039646 | AMEX60DDU001039646 |
| AMEX60DDU001006084 | LOC114842160[nr]\|ERV3-2[hs] |

| | |
|---|---|
| AMEX60DD043323 | DR999_PMT00942[nr]\|GCNT1[hs] |
| AMEX60DD047044 | CD247 |
| AMEX60DDU001031058 | AMEX60DDU001031058 |
| AMEX60DD022365 | DYNC1I1 |
| AMEX60DDU001007079 | CCT8 |
| AMEX60DD034057 | AMEX60DD034057 |
| AMEX60DD014249 | SEMA6B[nr] |
| AMEX60DD002727 | AMEX60DD002727 |
| AMEX60DD039814 | AMEX60DD039814 |
| AMEX60DD036782 | SNRNP27 |
| AMEX60DD011815 | SOS2 |
| AMEX60DDU001024192 | AMEX60DDU001024192 |
| AMEX60DD023398 | CHCHD6[hs] |
| AMEX60DD048657 | DOCK9 |
| AMEX60DDU001033763 | CIDEC |
| AMEX60DDU001018239 | AMEX60DDU001018239 |
| AMEX60DDU001039365 | AMEX60DDU001039365 |
| AMEX60DDU001021362 | AMEX60DDU001021362 |
| AMEX60DD007528 | CELSR1 |
| AMEX60DDU001041577 | AMEX60DDU001041577 |
| AMEX60DDU001025934 | AMEX60DDU001025934 |
| AMEX60DD007496 | MONAX_5E013469[nr]\|SLC2A13[hs] |
| AMEX60DDU001007203 | AMEX60DDU001007203 |
| AMEX60DD007324 | CDK2AP2 |
| AMEX60DDU001015211 | AMEX60DDU001015211 |
| AMEX60DD003059 | LOC103768643[nr]\|DIS3L2[hs] |
| AMEX60DD013853 | AMEX60DD013853 |
| AMEX60DD013857 | AMEX60DD013857 |
| AMEX60DD039761 | UBXN2B |
| AMEX60DD005934 | AMEX60DD005934 |
| AMEX60DDU001024595 | AMEX60DDU001024595 |
| AMEX60DD021671 | ZMYND11 |
| AMEX60DDU001000428 | LOC108416165[nr]\|HARBI1[hs] |
| AMEX60DD009682 | MONAX_5E008691[nr]\|ASIC2[hs] |
| AMEX60DDU001003976 | AMEX60DDU001003976 |
| AMEX60DDU001037988 | AMEX60DDU001037988 |
| AMEX60DD053251 | HSPA12A |
| AMEX60DD025805 | FD754_011651[nr]\|CPPED1[hs] |
| AMEX60DD030781 | LOC115476378[nr] |
| AMEX60DDU001032978 | AMEX60DDU001032978 |
| AMEX60DD006306 | AMEX60DD006306 |
| AMEX60DDU001034023 | AMEX60DDU001034023 |
| AMEX60DDU001040135 | AMEX60DDU001040135 |
| AMEX60DD056691 | LOC114789697[nr]\|ZNF420[hs] |
| AMEX60DD045988 | MFSD10 |

| | |
|---|---|
| AMEX60DD056332 | SPEG |
| AMEX60DD043671 | LOC115090008[nr]\|JCHAIN[hs] |
| AMEX60DD054928 | WDR81 |
| AMEX60DD002575 | LOC112546943[nr] |
| AMEX60DD022869 | FUNDC2[nr]\|FUNDC1[hs] |
| AMEX60DDU001035857 | AMEX60DDU001035857 |
| AMEX60DD053341 | C1H10ORF88[nr]\|C10ORF88[hs] |
| AMEX60DD042241 | CENPK |
| AMEX60DD025763 | Y1Q_0008358[nr]\|ARPC1A[hs] |
| AMEX60DD017142 | ROHU_008887[nr]\|NYNRIN[hs] |
| AMEX60DD009660 | E1301_TTI003913[nr] |
| AMEX60DD017671 | NKD1 |
| AMEX60DD008263 | NTN4 |
| AMEX60DDU001008856 | XELAEV_18021057MG[nr] |
| AMEX60DD002295 | WDR53 |
| AMEX60DDU001023966 | AMEX60DDU001023966 |
| AMEX60DD028883 | DR999_PMT05800[nr]\|PDLIM4[hs] |
| AMEX60DD032576 | LOC115088644[nr]\|EXT1[hs] |
| AMEX60DDU001020535 | LOC115482380[nr] |
| AMEX60DD041259 | ZNF300[nr] |
| AMEX60DD036902 | LOC101355707[nr]\|PDZD11[hs] |
| AMEX60DD040640 | AMEX60DD040640 |
| AMEX60DDU001025632 | AMEX60DDU001025632 |
| AMEX60DD052432 | MAPK8 |
| AMEX60DD012813 | AMEX60DD012813 |
| AMEX60DD045491 | LOC111947684[nr] |
| AMEX60DD038020 | NT5C3A |
| AMEX60DD053679 | HTR3B.L[nr]\|HTR3B[hs] |
| AMEX60DD051819 | LRRTM3 |
| AMEX60DD001253 | AMEX60DD001253 |
| AMEX60DD027325 | LOC106702273[nr] |
| AMEX60DD040398 | DSCC1 |
| AMEX60DDU001016502 | AMEX60DDU001016502 |
| AMEX60DDU001019929 | AMEX60DDU001019929 |
| AMEX60DD022740 | GASK1A[nr]\|HCG_2039481[hs] |
| AMEX60DDU001004719 | NYNRIN[hs] |
| AMEX60DDU001000355 | LOC114645493[nr]\|FLJ45337[hs] |
| AMEX60DDU001033298 | AMEX60DDU001033298 |
| AMEX60DDU001006444 | LOC115588169[nr] |
| AMEX60DDU001013062 | TSC22D2[nr] |
| AMEX60DDU001023457 | WDR3[nr]\|LOC100130764[hs] |
| AMEX60DD013478 | PARPI_0015173[nr]\|PLK2[hs] |
| AMEX60DD050937 | AMEX60DD050937 |
| AMEX60DD018790 | PALMD |
| AMEX60DD012736 | SENP3 |

| | |
|---|---|
| AMEX60DDU001019465 | AMEX60DDU001019465 |
| AMEX60DD007847 | SLC25A5[hs] |
| AMEX60DD005947 | KIAA0319L |
| AMEX60DDU001003927 | CACNA1A |
| AMEX60DD044432 | TMEM38B |
| AMEX60DD028383 | LOC101945345[nr] |
| AMEX60DDU001014531 | AMEX60DDU001014531 |
| AMEX60DD047056 | GPA33.L[nr]\|GPA33[hs] |
| AMEX60DD021064 | LOC115463443[nr]\|CAMKV[hs] |
| AMEX60DDU001025711 | LOC106568534[nr] |
| AMEX60DD037023 | CUNH8ORF48[nr] |
| AMEX60DDU001022748 | E1301_TTI003913[nr]\|NAG13[hs] |
| AMEX60DD053537 | LOC111165522[nr]\|NTM[hs] |
| AMEX60DD017453 | BRSK1[nr]\|BRSK2[hs] |
| AMEX60DD026223 | Z043_111252[nr]\|POLR3K[hs] |
| AMEX60DDU001010921 | AMEX60DDU001010921 |
| AMEX60DD020761 | RPUSD1 |
| AMEX60DDU001001649 | AMEX60DDU001001649 |
| AMEX60DD043672 | LOC115080730[nr] |
| AMEX60DDU001027436 | AMEX60DDU001027436 |
| AMEX60DDU001023944 | AMEX60DDU001023944 |
| AMEX60DD034807 | LOC115642042[nr]\|ZNF7[hs] |
| AMEX60DD016619 | DNAJA2 |
| AMEX60DD031122 | NOL11 |
| AMEX60DD028853 | SEPTIN8[nr] |
| AMEX60DDU001018518 | AMEX60DDU001018518 |
| AMEX60DD017861 | AMEX60DD017861 |
| AMEX60DD048176 | AMEX60DD048176 |
| AMEX60DD040448 | FER1L6 |
| AMEX60DD010896 | AMEX60DD010896 |
| AMEX60DDU001021013 | AMEX60DDU001021013 |
| AMEX60DDU001007902 | AMEX60DDU001007902 |
| AMEX60DDU001039579 | AMEX60DDU001039579 |
| AMEX60DD036520 | AARS2 |
| AMEX60DDU001011335 | AMEX60DDU001011335 |
| AMEX60DD045570 | SGCB.L[nr]\|SGCB[hs] |
| AMEX60DD047964 | NHS |
| AMEX60DD009029 | EOD39_16561[nr]\|MFSD4A[hs] |
| AMEX60DDU001006483 | PLXNA2 |
| AMEX60DD030506 | HEBP1 |
| AMEX60DDU001008535 | AMEX60DDU001008535 |
| AMEX60DD034770 | DZANK1 |
| AMEX60DDU001023003 | LOC115088534[nr] |
| AMEX60DD000684 | BRAP |
| AMEX60DDU001036784 | D9C73_028283[nr] |

| | |
|---|---|
| AMEX60DDU001039054 | LOC115469652[nr] |
| AMEX60DD055420 | FN1 |
| AMEX60DD024842 | AMEX60DD024842 |
| AMEX60DD052817 | GOLGA7B |
| AMEX60DD047214 | RIPPLY3.L[nr]\|RIPPLY3[hs] |
| AMEX60DD003650 | TCF12 |
| AMEX60DD025491 | AMEX60DD025491 |
| AMEX60DD049708 | AAMDC |
| AMEX60DDU001003826 | AMEX60DDU001003826 |
| AMEX60DD002465 | ZNF703 |
| AMEX60DD051485 | PLEKHM2 |
| AMEX60DDU001037385 | AMEX60DDU001037385 |
| AMEX60DDU001029935 | LOC107078102[nr] |
| AMEX60DD024341 | LOC115480389[nr]\|SAMD4B[hs] |
| AMEX60DD052196 | AMEX60DD052196 |
| AMEX60DDU001008698 | FANCA[nr] |
| AMEX60DD031421 | USP36 |
| AMEX60DD040794 | MROH1 |
| AMEX60DD012272 | AMEX60DD012272 |
| AMEX60DD020748 | AMEX60DD020748 |
| AMEX60DD024159 | AMEX60DD024159 |
| AMEX60DDU001000700 | LOC103278924[nr] |
| AMEX60DD033986 | HACE1.L[nr]\|HACE1[hs] |
| AMEX60DD051102 | MTHFR[nr] |
| AMEX60DD052556 | AMEX60DD052556 |
| AMEX60DD028463 | ATXN2L |
| AMEX60DD056604 | LOC114630077[nr]\|ZNF570[hs] |
| AMEX60DDU001027668 | AMEX60DDU001027668 |
| AMEX60DDU001038454 | AMEX60DDU001038454 |
| AMEX60DDU001002783 | AMEX60DDU001002783 |
| AMEX60DDU001031758 | AMEX60DDU001031758 |
| AMEX60DD031880 | AMEX60DD031880 |
| AMEX60DD018385 | SLC44A3 |
| AMEX60DDU001010892 | LOC115384260[nr] |
| AMEX60DD050648 | LOC113746826[nr] |
| AMEX60DD035920 | MCFD2 |
| AMEX60DD037225 | TMEM255A |
| AMEX60DD007066 | TIMP3 |
| AMEX60DDU001032818 | AMEX60DDU001032818 |
| AMEX60DD011272 | AMEX60DD011272 |
| AMEX60DD054031 | CCDC15[nr] |
| AMEX60DD053878 | ARCN1 |
| AMEX60DD020647 | UBE2I |
| AMEX60DD039837 | LOC114054076[nr]\|VCPIP1[hs] |
| AMEX60DD006249 | TMEM243[hs] |

| | |
|---|---|
| AMEX60DDU001025368 | LOC108698892[nr]\|LOC105373926[hs] |
| AMEX60DDU001028534 | AMEX60DDU001028534 |
| AMEX60DDU001010119 | AMEX60DDU001010119 |
| AMEX60DDU001017717 | AMEX60DDU001017717 |
| AMEX60DD014827 | FDPS[nr] |
| AMEX60DDU001022385 | ROHU_019343[nr]\|ERVI-1[hs] |
| AMEX60DD050893 | ENTPD2 |
| AMEX60DD034442 | NPHP1 |
| AMEX60DDU001039805 | AMEX60DDU001039805 |
| AMEX60DD011491 | CGRRF1 |
| AMEX60DD032248 | LOC108803380[nr]\|ZNF268[hs] |
| AMEX60DDU001041785 | ROHU_035668[nr] |
| AMEX60DD054661 | DR999_PMT03724[nr]\|DHX40[hs] |
| AMEX60DD047803 | AMEX60DD047803 |
| AMEX60DD041804 | ONECUT2.S[nr]\|ONECUT2[hs] |
| AMEX60DD031647 | BRD4 |
| AMEX60DD052195 | VDAC2 |
| AMEX60DDU001034126 | AMEX60DDU001034126 |
| AMEX60DDU001035605 | AMEX60DDU001035605 |
| AMEX60DD011430 | AMEX60DD011430 |
| AMEX60DDU001038865 | AMEX60DDU001038865 |
| AMEX60DD019383 | ALG6[nr] |
| AMEX60DD040124 | FRAT1[nr]\|FRAT2[hs] |
| AMEX60DD050609 | STOM |
| AMEX60DD051144 | LOC114595149[nr] |
| AMEX60DD009022 | SLC45A3 |
| AMEX60DDU001041243 | AMEX60DDU001041243 |
| AMEX60DDU001042212 | AMEX60DDU001042212 |
| AMEX60DD020906 | PALB2[nr] |
| AMEX60DDU001027041 | AMEX60DDU001027041 |
| AMEX60DDU001010590 | AMEX60DDU001010590 |
| AMEX60DD049237 | N4BP2L1 |
| AMEX60DD045398 | AMEX60DD045398 |
| AMEX60DD031229 | LOC115090335[nr] |
| AMEX60DD031173 | RGS11.L[nr]\|RGS9[hs] |
| AMEX60DD031661 | AMEX60DD031661 |
| AMEX60DDU001032931 | AMEX60DDU001032931 |
| AMEX60DDU001015540 | AMEX60DDU001015540 |
| AMEX60DDU001028778 | AMEX60DDU001028778 |
| AMEX60DD033680 | ELOVL4 |
| AMEX60DDU001032388 | AMEX60DDU001032388 |
| AMEX60DD008050 | COPG2 |
| AMEX60DD009696 | LOC104568388[nr]\|ASIC2[hs] |
| AMEX60DDU001019244 | AMEX60DDU001019244 |
| AMEX60DDU001001716 | AMEX60DDU001001716 |

| | |
| --- | --- |
| AMEX60DD055524 | DIP2A |
| AMEX60DDU001029939 | AMEX60DDU001029939 |
| AMEX60DD047827 | EIF5B |
| AMEX60DD026292 | RHBDL1 |
| AMEX60DD007455 | CCDC71L |
| AMEX60DD012084 | ZFYVE1 |
| AMEX60DD018222 | CACYBP.S[nr]\|CACYBP[hs] |
| AMEX60DD032844 | MCM3 |
| AMEX60DDU001031060 | AMEX60DDU001031060 |
| AMEX60DD022766 | LOC104403639[nr]\|KAT2B[hs] |
| AMEX60DDU001023265 | AMEX60DDU001023265 |
| AMEX60DDU001005754 | AMEX60DDU001005754 |
| AMEX60DD010401 | TBCE |
| AMEX60DDU001036833 | AMEX60DDU001036833 |
| AMEX60DDU001039542 | AMEX60DDU001039542 |
| AMEX60DD008229 | TBC1D30 |
| AMEX60DDU001041013 | LOC115356824[nr] |
| AMEX60DD023672 | CACNB4[nr] |
| AMEX60DD053398 | AMEX60DD053398 |
| AMEX60DD003880 | ADPGK |
| AMEX60DD009822 | LOC114430585[nr]\|ENV[hs] |
| AMEX60DDU001009686 | LOC102351696[nr] |
| AMEX60DDU001012673 | AMEX60DDU001012673 |
| AMEX60DDU001012117 | AMEX60DDU001012117 |
| AMEX60DDU001025854 | AMEX60DDU001025854 |
| AMEX60DD029933 | IKZF4 |
| AMEX60DD055728 | LOC108701357[nr]\|SCN2A[hs] |
| AMEX60DD032217 | AMEX60DD032217 |
| AMEX60DD024767 | LOC105909761[nr]\|TRAPPC6B[hs] |
| AMEX60DD017854 | AMEX60DD017854 |
| AMEX60DD056802 | AMEX60DD056802 |
| AMEX60DD003417 | FEM1B |
| AMEX60DDU001006838 | AMEX60DDU001006838 |
| AMEX60DD036073 | VASH2[hs] |
| AMEX60DD002507 | AMEX60DD002507 |
| AMEX60DD051260 | AMEX60DD051260 |
| AMEX60DD054708 | GEMIN4 |
| AMEX60DDU001007539 | AMEX60DDU001007539 |
| AMEX60DDU001027990 | GEMIN8 |
| AMEX60DD049964 | AMEX60DD049964 |
| AMEX60DD054600 | CIB84_003366[nr]\|USP32[hs] |
| AMEX60DDU001007462 | ROHU_019343[nr] |
| AMEX60DDU001008986 | AMEX60DDU001008986 |
| AMEX60DD017801 | E1301_TTI023775[nr]\|UNKNOWN[hs] |
| AMEX60DDU001031920 | AMEX60DDU001031920 |

| | |
|---|---|
| AMEX60DD046358 | LOC115087545[nr] |
| AMEX60DD041820 | NEDD4L |
| AMEX60DD017316 | PLEKHA4[hs] |
| AMEX60DD010831 | COL11A2[nr]\|COL5A1[hs] |
| AMEX60DD006842 | AMEX60DD006842 |
| AMEX60DD049481 | LOC111151376[nr]\|METTL16[hs] |
| AMEX60DD010417 | LOC115468296[nr]\|TRIM39[hs] |
| AMEX60DD029600 | LOC115084588[nr]\|CDK4[hs] |
| AMEX60DD050358 | EYF80_031112[nr] |
| AMEX60DDU001017432 | AMEX60DDU001017432 |
| AMEX60DDU001029987 | LOC101952591[nr] |
| AMEX60DDU001005978 | AMEX60DDU001005978 |
| AMEX60DD049132 | VPS36 |
| AMEX60DDU001009999 | AMEX60DDU001009999 |
| AMEX60DD049353 | EEF1AKMT1 |
| AMEX60DD030922 | AMEX60DD030922 |
| AMEX60DDU001007277 | DR999_PMT16752[nr]\|CCNE1[hs] |
| AMEX60DDU001015727 | AMEX60DDU001015727 |
| AMEX60DDU001033456 | AMEX60DDU001033456 |
| AMEX60DD022855 | PARPI_0007353[nr] |
| AMEX60DD035312 | LOC115094349[nr]\|ZNF567[hs] |
| AMEX60DDU001003336 | AMEX60DDU001003336 |
| AMEX60DDU001021595 | AMEX60DDU001021595 |
| AMEX60DDU001022069 | AMEX60DDU001022069 |
| AMEX60DD028619 | RPS5 |
| AMEX60DDU001031563 | AMEX60DDU001031563 |
| AMEX60DD012916 | LOC115457824[nr]\|SLC16A13[hs] |
| AMEX60DD002110 | ANKMY1 |
| AMEX60DD027457 | SNAI1[nr]\|SNAI2[hs] |
| AMEX60DD028048 | LOC115094089[nr] |
| AMEX60DD004381 | PGGHG |
| AMEX60DD026529 | LOC115094352[nr]\|ZKSCAN8[hs] |
| AMEX60DDU001038802 | LREO_3[nr] |
| AMEX60DD029680 | LARP4 |
| AMEX60DDU001020750 | AMEX60DDU001020750 |
| AMEX60DD024424 | LOC115073274[nr]\|MEIS1[hs] |
| AMEX60DD052605 | LOC108696196[nr] |
| AMEX60DD017351 | MYADM |
| AMEX60DD007745 | AMEX60DD007745 |
| AMEX60DD037651 | BCORL1[nr] |
| AMEX60DD038347 | LOC115085038[nr]\|ZNF624[hs] |
| AMEX60DD022737 | LOC104368984[nr]\|SNRK[hs] |
| AMEX60DD035793 | LOC115086984[nr]\|SPTLC3[hs] |
| AMEX60DD005083 | CAPRIN1 |
| AMEX60DD048174 | TMTC4 |

| | |
|---|---|
| AMEX60DDU001019610 | AMEX60DDU001019610 |
| AMEX60DD014307 | EEF2 |
| AMEX60DD012100 | ACTN1 |
| AMEX60DD051110 | MAD2L2[nr] |
| AMEX60DD020853 | D4764_01G0014180[nr]\|RAB26[hs] |
| AMEX60DD010662 | LOC115458831[nr]\|TRIM39[hs] |
| AMEX60DD055870 | MMADHC |
| AMEX60DDU001023807 | WDR41 |
| AMEX60DD005142 | BRD2 |
| AMEX60DD033283 | CPSF3 |
| AMEX60DDU001013152 | AMEX60DDU001013152 |
| AMEX60DD055366 | POFUT2 |
| AMEX60DD052782 | COX15.L[nr]\|COX15[hs] |
| AMEX60DDU001030741 | LOC106702022[nr] |
| AMEX60DD044605 | AMEX60DD044605 |
| AMEX60DDU001021737 | AMEX60DDU001021737 |
| AMEX60DDU001010335 | DPX16_21124[nr] |
| AMEX60DD018619 | RNASEL |
| AMEX60DDU001023353 | AMEX60DDU001023353 |
| AMEX60DD044185 | AP1AR |
| AMEX60DD053862 | HMBS.2.S[nr] |
| AMEX60DD052388 | LOC115636748[nr] |
| AMEX60DD035289 | YIPF4 |
| AMEX60DDU001036197 | AMEX60DDU001036197 |
| AMEX60DD051836 | NDST2[hs] |
| AMEX60DDU001015967 | DPX16_23792[nr]\|ENV[hs] |
| AMEX60DD017764 | MMP2 |
| AMEX60DD041413 | LOC115462780[nr] |
| AMEX60DDU001021302 | AMEX60DDU001021302 |
| AMEX60DDU001032166 | AMEX60DDU001032166 |
| AMEX60DD050674 | CARD9 |
| AMEX60DD032386 | LOC115650587[nr]\|RNH1[hs] |
| AMEX60DD039252 | DIPK1C |
| AMEX60DD027075 | AMEX60DD027075 |
| AMEX60DDU001037171 | AMEX60DDU001037171 |
| AMEX60DD006169 | D9C73_028124[nr] |
| AMEX60DD006353 | ATP2B1[hs] |
| AMEX60DD035927 | CRIPT |
| AMEX60DD002185 | SERPINE2 |
| AMEX60DD053257 | CACUL1 |
| AMEX60DD033640 | LOC115027361[nr]\|MYO6[hs] |
| AMEX60DD037492 | GPC4 |
| AMEX60DD044675 | CENPE[hs] |
| AMEX60DD021654 | NCAPG2[hs] |
| AMEX60DD021930 | N/A |

| | |
| --- | --- |
| AMEX60DD030526 | ABCC3 |
| AMEX60DD011059 | CLBA1 |
| AMEX60DD007600 | AMEX60DD007600 |
| AMEX60DD035300 | AMEX60DD035300 |
| AMEX60DD045086 | AMEX60DD045086 |
| AMEX60DD049581 | AMEX60DD049581 |
| AMEX60DDU001036095 | AMEX60DDU001036095 |
| AMEX60DD048318 | EIF4A3[nr] |
| AMEX60DD011863 | RTN1 |
| AMEX60DD024223 | UBA1[nr] |
| AMEX60DD027604 | TP53RK |
| AMEX60DDU001039629 | D9C73_028124[nr] |
| AMEX60DDU001000964 | LOC106702273[nr]\|ENV[hs] |
| AMEX60DDU001002810 | AMEX60DDU001002810 |
| AMEX60DD004621 | LOC107314200[nr]\|CYB561A3[hs] |
| AMEX60DD012101 | DCAF5 |
| AMEX60DD007347 | LOC113076235[nr] |
| AMEX60DD046084 | LOC106702273[nr]\|ENV[hs] |
| AMEX60DD035418 | VRK2 |
| AMEX60DD034954 | ZDHHC14 |
| AMEX60DD000363 | SLC2A11 |
| AMEX60DD054863 | KIAA0100 |
| AMEX60DD041431 | LOC115082284[nr] |
| AMEX60DD035084 | AHCTF1 |
| AMEX60DDU001000764 | LOC106704867[nr] |
| AMEX60DD012004 | LOC106702273[nr] |
| AMEX60DDU001038490 | LOC115816455[nr] |
| AMEX60DDU001013335 | AMEX60DDU001013335 |
| AMEX60DD017064 | LOC102363937[nr] |
| AMEX60DD015092 | ADAR1[nr]\|ADAR[hs] |
| AMEX60DD010619 | C2H6ORF47[nr] |
| AMEX60DD056213 | SMARCAL1 |
| AMEX60DD052709 | JAKMIP3 |
| AMEX60DD036286 | LBR |
| AMEX60DD056666 | LOC113066249[nr]\|C17ORF113[hs] |
| AMEX60DD033289 | LOC103306284[nr] |
| AMEX60DD019282 | SRSF11 |
| AMEX60DD025970 | MED9 |
| AMEX60DD022607 | ATP2C1 |
| AMEX60DD012786 | XB5717875.L[PROVISIONAL:PLAC8][nr]\|PLAC8L1[hs] |
| AMEX60DD007875 | LOC109937126[nr] |
| AMEX60DD032544 | PARPI_0030375[nr]\|FNDC4[hs] |
| AMEX60DDU001036848 | LOC102461666[nr] |
| AMEX60DD016699 | ZNF536 |
| AMEX60DD036798 | LOC115130707[nr] |

| | |
| --- | --- |
| AMEX60DDU001006205 | AMEX60DDU001006205 |
| AMEX60DDU001005358 | DPX16_21124[nr] |
| AMEX60DD055784 | TANK |
| AMEX60DDU001025577 | AMEX60DDU001025577 |
| AMEX60DD008743 | GRM4 |
| AMEX60DD030910 | AMEX60DD030910 |
| AMEX60DDU001000436 | LOC112844208[nr] |
| AMEX60DD018590 | ARPC5 |
| AMEX60DD016938 | ANKRD27 |
| AMEX60DD052723 | EBF3 |
| AMEX60DDU001001790 | AMEX60DDU001001790 |
| AMEX60DDU001031288 | AMEX60DDU001031288 |
| AMEX60DD054854 | AMEX60DD054854 |
| AMEX60DDU001005894 | AMEX60DDU001005894 |
| AMEX60DD055838 | KCNJ3[hs] |
| AMEX60DDU001013780 | AMEX60DDU001013780 |
| AMEX60DD004411 | AMEX60DD004411 |
| AMEX60DDU001010694 | AMEX60DDU001010694 |
| AMEX60DD032308 | LOC108803380[nr]\|ZNF300[hs] |
| AMEX60DD054574 | AMEX60DD054574 |
| AMEX60DD004986 | GAS2 |
| AMEX60DD035825 | LOC104311800[nr]\|KIF16B[hs] |
| AMEX60DD015982 | LOC115076338[nr]\|ARHGAP33[hs] |
| AMEX60DD014030 | SIN3B |
| AMEX60DDU001016621 | AMEX60DDU001016621 |
| AMEX60DD016202 | LRRC4B[nr]\|LRRC4C[hs] |
| AMEX60DD042516 | AMEX60DD042516 |
| AMEX60DDU001034691 | PRDM9 |
| AMEX60DD013446 | ARRB2 |
| AMEX60DDU001002450 | AMEX60DDU001002450 |
| AMEX60DDU001027327 | LOC111559200[nr] |
| AMEX60DDU001003757 | AMEX60DDU001003757 |
| AMEX60DDU001019681 | FKBP1A |
| AMEX60DDU001021899 | PARPI_0026573[nr] |
| AMEX60DD007441 | AMEX60DD007441 |
| AMEX60DDU001032562 | AMEX60DDU001032562 |
| AMEX60DD013451 | LOC112547415[nr] |
| AMEX60DD040555 | LOC115014274[nr] |
| AMEX60DD056358 | TUBA1B[hs] |
| AMEX60DD049843 | AMEX60DD049843 |
| AMEX60DDU001041043 | AMEX60DDU001041043 |
| AMEX60DDU001016446 | AMEX60DDU001016446 |
| AMEX60DDU001034825 | LOC116221390[nr] |
| AMEX60DD016753 | AMEX60DD016753 |
| AMEX60DD023319 | AMEX60DD023319 |

| | |
|---|---|
| AMEX60DD052383 | LOC101404545[nr]\|SDHB[hs] |
| AMEX60DD025281 | AMEX60DD025281 |
| AMEX60DD014337 | TJP3 |
| AMEX60DDU001001896 | PLEKHO1 |
| AMEX60DDU001032031 | LOC115464390[nr] |
| AMEX60DD021360 | WDR48 |
| AMEX60DDU001037726 | PARPI_0029192[nr] |
| AMEX60DD008079 | PODXL |
| AMEX60DD037265 | AMEX60DD037265 |
| AMEX60DD050911 | TRUB2 |
| AMEX60DDU001000065 | AMEX60DDU001000065 |
| AMEX60DDU001013911 | AMEX60DDU001013911 |
| AMEX60DD022141 | AB205_0039590[nr]\|SLC25A40[hs] |
| AMEX60DDU001023427 | AMEX60DDU001023427 |
| AMEX60DD055823 | XELAEV_18000510MG[nr] |
| AMEX60DD035845 | FBXO48 |
| AMEX60DDU001029319 | AMEX60DDU001029319 |
| AMEX60DD028304 | LOC111559199[nr] |
| AMEX60DD024336 | AMEX60DD024336 |
| AMEX60DD009840 | HEXIM1 |
| AMEX60DDU001024028 | AMEX60DDU001024028 |
| AMEX60DD023660 | PFKFB4 |
| AMEX60DD049778 | PLEKHB1[hs] |
| AMEX60DDU001008127 | AMEX60DDU001008127 |
| AMEX60DD054150 | LOC115096860[nr]\|CYB5D2[hs] |
| AMEX60DD017913 | LOC114603431[nr]\|HSPA8[hs] |
| AMEX60DD010503 | DDX39B |
| AMEX60DDU001042063 | GSONMT00033136001[nr] |
| AMEX60DD032122 | TSC22D2 |
| AMEX60DD032370 | XELAEV_18037867MG[nr] |
| AMEX60DD041063 | AMEX60DD041063 |
| AMEX60DD006218 | THAP9 |
| AMEX60DD017624 | SLC7A10 |
| AMEX60DDU001021069 | AMEX60DDU001021069 |
| AMEX60DD038962 | GALNT1[hs] |
| AMEX60DDU001012544 | AMEX60DDU001012544 |
| AMEX60DDU001009860 | LOC106733090[nr] |
| AMEX60DDU001022628 | LOC106493213[nr]\|TNFRSF6B[hs] |
| AMEX60DD025067 | NTPCR |
| AMEX60DD014358 | FZR1 |
| AMEX60DD049185 | SMAD9 |
| AMEX60DD010484 | LOC115081002[nr]\|SEC22B[hs] |
| AMEX60DD002712 | PXYLP1 |
| AMEX60DD052811 | R3HCC1L[nr]\|LOC142820[hs] |
| AMEX60DDU001030239 | AMEX60DDU001030239 |

| | |
|---|---|
| AMEX60DD030430 | ROHU_035406[nr] |
| AMEX60DD026964 | MRGBP |
| AMEX60DD013885 | DR999_PMT10745[nr]\|KCNN2[hs] |
| AMEX60DD032819 | LOC102371230[nr] |
| AMEX60DDU001006930 | AB205_0134110[nr] |
| AMEX60DD042906 | LMNB1 |
| AMEX60DD027198 | PDRG1 |
| AMEX60DDU001041847 | AMEX60DDU001041847 |
| AMEX60DD049620 | TYR[hs] |
| AMEX60DD047409 | AMEX60DD047409 |
| AMEX60DD011369 | ORF2[nr] |
| AMEX60DD014893 | AMEX60DD014893 |
| AMEX60DD003579 | BTBD1 |
| AMEX60DD048976 | LOC102361187[nr]\|WBP4[hs] |
| AMEX60DDU001000715 | ROHU_016695[nr]\|HARBI1[hs] |
| AMEX60DD050880 | UAP1L1 |
| AMEX60DDU001007771 | AMEX60DDU001007771 |
| AMEX60DD013773 | PLPP2 |
| AMEX60DD041288 | ZNF501[hs] |
| AMEX60DD024979 | SPTBN2[nr]\|SPTBN1[hs] |
| AMEX60DD016687 | POP4 |
| AMEX60DD049582 | SLC36A4 |
| AMEX60DD018004 | CANSWER[nr] |
| AMEX60DD008910 | MOV10 |
| AMEX60DD051994 | NCOA4 |
| AMEX60DDU001030897 | AMEX60DDU001030897 |
| AMEX60DD007428 | WASL |
| AMEX60DD033280 | IAH1 |
| AMEX60DD036415 | AMEX60DD036415 |
| AMEX60DD018000 | LOC115475483[nr]\|IRGC[hs] |
| AMEX60DD044496 | AMEX60DD044496 |
| AMEX60DDU001003794 | LOC107526635[nr]\|COG5[hs] |
| AMEX60DDU001011858 | AMEX60DDU001011858 |
| AMEX60DD047711 | ARGLU1 |
| AMEX60DD030963 | LOC115090940[nr] |
| AMEX60DD005662 | UBXN11 |
| AMEX60DD047357 | AMEX60DD047357 |
| AMEX60DD005434 | AMEX60DD005434 |
| AMEX60DDU001015419 | AMEX60DDU001015419 |
| AMEX60DDU001020371 | LOC102356084[nr] |
| AMEX60DDU001015746 | AMEX60DDU001015746 |
| AMEX60DD010428 | LOC115468282[nr]\|TRIM39[hs] |
| AMEX60DD046554 | PRDM7[nr]\|PRDM9[hs] |
| AMEX60DD005249 | VMD2[nr] |
| AMEX60DD045331 | AMEX60DD045331 |

| | |
| --- | --- |
| AMEX60DDU001017334 | ZMIZ1 |
| AMEX60DDU001012533 | AMEX60DDU001012533 |
| AMEX60DDU001025943 | AMEX60DDU001025943 |
| AMEX60DD054229 | AMEX60DD054229 |
| AMEX60DD047848 | TBC1D8 |
| AMEX60DD024429 | AMEX60DD024429 |
| AMEX60DD053898 | SCN4B |
| AMEX60DD000216 | LOC115479915[nr]\|NOC4L[hs] |
| AMEX60DD046116 | LOC103535761[nr]\|RNF103[hs] |
| AMEX60DD020285 | CLCN7 |
| AMEX60DDU001004388 | AMEX60DDU001004388 |
| AMEX60DD018057 | DEDD2 |
| AMEX60DDU001037346 | XELAEV_18000510MG[nr] |
| AMEX60DD028517 | EIF6 |
| AMEX60DDU001027226 | GSONMT00055939001[nr] |
| AMEX60DDU001038142 | LOC114455105[nr] |
| AMEX60DD032605 | AGBL5 |
| AMEX60DD024921 | FRMD8 |
| AMEX60DD017808 | FBXL8 |
| AMEX60DD040104 | TRIQK |
| AMEX60DD011400 | VRK1 |
| AMEX60DDU001004259 | D9C73_028124[nr] |
| AMEX60DDU001026184 | AMEX60DDU001026184 |
| AMEX60DD028339 | SEZ6L2 |
| AMEX60DD053753 | PPP2R1B[nr]\|PPP2R1A[hs] |
| AMEX60DD045256 | LOC114603845[nr]\|HPF1[hs] |
| AMEX60DD025332 | PRDX5 |
| AMEX60DD024872 | LOC115072943[nr] |
| AMEX60DD039871 | SULF1 |
| AMEX60DD053680 | USP28 |
| AMEX60DD017547 | MLYCD |
| AMEX60DDU001015821 | PARPI_0022647[nr] |
| AMEX60DDU001012355 | PLEKHM1 |
| AMEX60DD019826 | ATP6V0B |
| AMEX60DD056629 | LOC114789697[nr]\|ZNF347[hs] |
| AMEX60DD002247 | DR999_PMT13586[nr]\|PASK[hs] |
| AMEX60DD008224 | LLPH[nr]\|LOC100128533[hs] |
| AMEX60DD040906 | ZNF432[nr]\|ZNF268[hs] |
| AMEX60DD046860 | WDR3.S[nr]\|WDR3[hs] |
| AMEX60DD006547 | LOC102346083[nr]\|CHST1[hs] |
| AMEX60DD056206 | E1301_TTI023775[nr]\|LOC100130764[hs] |
| AMEX60DDU001027027 | LOC103282875[nr]\|RTL1[hs] |
| AMEX60DD056509 | LOC114789697[nr]\|ZNF300[hs] |
| AMEX60DDU001019461 | AMEX60DDU001019461 |
| AMEX60DDU001021442 | ROHU_019343[nr]\|ENV[hs] |

| | |
|---|---|
| AMEX60DDU001030551 | AMEX60DDU001030551 |
| AMEX60DD030104 | LOC108786316[nr]\|GM2A[hs] |
| AMEX60DD046400 | LOC106738122[nr]\|CLEC4F[hs] |
| AMEX60DD052839 | MORN4 |
| AMEX60DD007062 | AMEX60DD007062 |
| AMEX60DD038979 | N311_10539[nr]\|PTPN3[hs] |
| AMEX60DD008022 | AMEX60DD008022 |
| AMEX60DD025135 | LOC115096634[nr] |
| AMEX60DD020419 | NME3 |
| AMEX60DD001606 | AMEX60DD001606 |
| AMEX60DD028125 | HBG2[hs] |
| AMEX60DDU001013633 | AMEX60DDU001013633 |
| AMEX60DD030137 | AMEX60DD030137 |
| AMEX60DD004359 | EOD39_22174[nr] |
| AMEX60DD037229 | LOC108264080[nr] |
| AMEX60DD018513 | RGS13 |
| AMEX60DD026854 | LOC115371064[nr] |
| AMEX60DD029388 | AMEX60DD029388 |
| AMEX60DD052342 | ZBTB17 |
| AMEX60DD046204 | DDRGK1 |
| AMEX60DD020436 | FBXL16 |
| AMEX60DD021037 | LOC102365697[nr]\|MDFIC[hs] |
| AMEX60DDU001037585 | AMEX60DDU001037585 |
| AMEX60DD009348 | N/A |
| AMEX60DD046078 | CTBP1 |
| AMEX60DD029881 | PYM1 |
| AMEX60DD003346 | UNC45A |
| AMEX60DD036993 | AR |
| AMEX60DDU001011009 | LOC115575973[nr] |
| AMEX60DDU001023644 | AMEX60DDU001023644 |
| AMEX60DD033411 | AAES_113820[nr]\|CSMD1[hs] |
| AMEX60DDU001009806 | AMEX60DDU001009806 |
| AMEX60DD047581 | CCDC80 |
| AMEX60DD029389 | LOC114789697[nr]\|ZNF585B[hs] |
| AMEX60DD000132 | LOC115100255[nr]\|C22ORF39[hs] |
| AMEX60DD019091 | XELAEV_18000510MG[nr] |
| AMEX60DD055921 | ZNFX1 |
| AMEX60DDU001030025 | AMEX60DDU001030025 |
| AMEX60DD026577 | LOC115078355[nr] |
| AMEX60DD001939 | LOC101388887[nr]\|COMMD2[hs] |
| AMEX60DD025448 | AMEX60DD025448 |
| AMEX60DD011667 | NRDE2 |
| AMEX60DD051603 | CASP9 |
| AMEX60DD033890 | NDUFAF4 |
| AMEX60DD046475 | WDR54 |

| | |
| --- | --- |
| AMEX60DD010271 | AMEX60DD010271 |
| AMEX60DD045527 | LOC107298655[nr]\|CLOCK[hs] |
| AMEX60DDU001018168 | AMEX60DDU001018168 |
| AMEX60DD050526 | HSPA5 |
| AMEX60DD048402 | PCYT1B |
| AMEX60DD049128 | NEK3 |
| AMEX60DD045609 | GUF1 |
| AMEX60DD021050 | CDK20[nr] |
| AMEX60DDU001040232 | AMEX60DDU001040232 |
| AMEX60DD055453 | PRLH[nr] |
| AMEX60DD031641 | AMEX60DD031641 |
| AMEX60DD032518 | AMEX60DD032518 |
| AMEX60DDU001006653 | DNAH10[nr] |
| AMEX60DD003195 | IL1RAP |
| AMEX60DDU001031386 | AMEX60DDU001031386 |
| AMEX60DD055811 | DR999_PMT01839[nr]\|ACVR1[hs] |
| AMEX60DDU001007040 | CHD8 |
| AMEX60DD044423 | KLF4.S[nr]\|KLF4[hs] |
| AMEX60DDU001033491 | LOC115090287[nr] |
| AMEX60DDU001032851 | LOC108698892[nr] |
| AMEX60DD017120 | CTU2 |
| AMEX60DDU001002301 | AMEX60DDU001002301 |
| AMEX60DDU001038590 | AMEX60DDU001038590 |
| AMEX60DD012967 | AMEX60DD012967 |
| AMEX60DD053580 | APLP2[hs] |
| AMEX60DD007593 | ZDHHC17 |
| AMEX60DDU001005199 | VWA8[nr] |
| AMEX60DDU001034715 | AMEX60DDU001034715 |
| AMEX60DDU001025081 | AMEX60DDU001025081 |
| AMEX60DD006493 | FBLN1 |
| AMEX60DDU001013376 | AMEX60DDU001013376 |
| AMEX60DDU001006809 | AMEX60DDU001006809 |
| AMEX60DD046326 | LOC115466189[nr] |
| AMEX60DD007122 | LOC115370421[nr] |
| AMEX60DD017003 | PSMD7[nr] |
| AMEX60DD034158 | AMEX60DD034158 |
| AMEX60DDU001004808 | MED27 |
| AMEX60DD011547 | PLEKHG3 |
| AMEX60DD001865 | C9H3ORF33[nr]\|C3ORF33[hs] |
| AMEX60DD027677 | CD40[nr] |
| AMEX60DD015410 | PFDN1 |
| AMEX60DDU001020558 | LOC107115798[nr]\|ZNF135[hs] |
| AMEX60DD037384 | AMEX60DD037384 |
| AMEX60DDU001037949 | AMEX60DDU001037949 |
| AMEX60DD019670 | BEND5[nr]\|AGBL4[hs] |

| | |
|---|---|
| AMEX60DD040694 | TIGD5 |
| AMEX60DD046509 | WBP1 |
| AMEX60DDU001014814 | AMEX60DDU001014814 |
| AMEX60DD051169 | RBP7 |
| AMEX60DD032129 | DNTS_030177[nr]\|C19ORF53[hs] |
| AMEX60DD028368 | LOC115426258[nr] |
| AMEX60DD055966 | ZRANB3 |
| AMEX60DD000447 | AMEX60DD000447 |
| AMEX60DD023243 | PRRT3 |
| AMEX60DD005069 | DR999_PMT05276[nr] |
| AMEX60DDU001014861 | AMEX60DDU001014861 |
| AMEX60DDU001029100 | AMEX60DDU001029100 |
| AMEX60DD054128 | MRM1 |
| AMEX60DD054324 | LOC112110133[nr]\|TYW1[hs] |
| AMEX60DD003265 | AMEX60DD003265 |
| AMEX60DD033719 | DOPEY1[nr]\|DOP1A[hs] |
| AMEX60DD029976 | PRKAG1 |
| AMEX60DDU001014791 | LOC103003043[nr]\|YBX1[hs] |
| AMEX60DD056205 | PECR |
| AMEX60DDU001019076 | AMEX60DDU001019076 |
| AMEX60DDU001001937 | AMEX60DDU001001937 |
| AMEX60DDU001020965 | RHBDF2[nr] |
| AMEX60DD016616 | LOC102977844[nr]\|C16ORF87[hs] |
| AMEX60DDU001035958 | AMEX60DDU001035958 |
| AMEX60DDU001024481 | AMEX60DDU001024481 |
| AMEX60DDU001036782 | D4764_20G0003880[nr] |
| AMEX60DD055191 | C2ORF88[hs] |
| AMEX60DDU001039601 | AMEX60DDU001039601 |
| AMEX60DD008175 | KRR1 |
| AMEX60DD021391 | OXSR1 |
| AMEX60DD051631 | HIF1AN |
| AMEX60DDU001007469 | AMEX60DDU001007469 |
| AMEX60DDU001025879 | SYNE3 |
| AMEX60DDU001007717 | AMEX60DDU001007717 |
| AMEX60DDU001009763 | AMEX60DDU001009763 |
| AMEX60DD054046 | MNT |
| AMEX60DDU001002937 | AMEX60DDU001002937 |
| AMEX60DD020988 | AMEX60DD020988 |
| AMEX60DD047220 | CBR1.1[nr]\|CBR1[hs] |
| AMEX60DDU001010272 | AMEX60DDU001010272 |
| AMEX60DDU001024055 | LOC108876640[nr] |
| AMEX60DD014583 | TIMM13 |
| AMEX60DD015462 | POLR2C |
| AMEX60DD045218 | AMEX60DD045218 |
| AMEX60DDU001029380 | LOC102462795[nr] |

| | |
| --- | --- |
| AMEX60DD027128 | MGC52622[nr]\|SDCBP[hs] |
| AMEX60DDU001011611 | AMEX60DDU001011611 |
| AMEX60DDU001015225 | AMEX60DDU001015225 |
| AMEX60DDU001013644 | LOC115460730[nr]\|NAG13[hs] |
| AMEX60DD010402 | CCDC130 |
| AMEX60DD015680 | AMEX60DD015680 |
| AMEX60DD054809 | BLMH |
| AMEX60DD028067 | LOC115475565[nr]\|PARP2[hs] |
| AMEX60DDU001032537 | AMEX60DDU001032537 |
| AMEX60DD004576 | LOC106706246[nr] |
| AMEX60DD040426 | LOC102936166[nr]\|C8ORF76[hs] |
| AMEX60DD043679 | NAAA |
| AMEX60DD014104 | LSM4 |
| AMEX60DD048251 | UPF3A |
| AMEX60DD029212 | ENTHD1 |
| AMEX60DD011148 | NEK9 |
| AMEX60DD039426 | LOC100565496[nr]\|MYL12B[hs] |
| AMEX60DDU001037265 | AMEX60DDU001037265 |
| AMEX60DDU001013895 | AMEX60DDU001013895 |
| AMEX60DD043453 | PSIP1 |
| AMEX60DD006120 | LOC108803450[nr]\|ZNF268[hs] |
| AMEX60DD011861 | PCNX4 |
| AMEX60DD041929 | LOC102461666[nr] |
| AMEX60DDU001002821 | PPP6R2 |
| AMEX60DD056515 | ZNF878[nr]\|ZNF79[hs] |
| AMEX60DD023485 | NR2C2 |
| AMEX60DD024775 | LOC102352047[nr] |
| AMEX60DD023926 | MITF |
| AMEX60DD029691 | B4GAT1 |
| AMEX60DD036611 | PRDM9 |
| AMEX60DD054898 | ASPRV1[nr] |
| AMEX60DD017792 | D4764_09G0009520[nr] |
| AMEX60DD053087 | DUSP5 |
| AMEX60DD006056 | AMEX60DD006056 |
| AMEX60DD010278 | CACNB1 |
| AMEX60DD005593 | FGR[nr]\|FYN[hs] |
| AMEX60DD052492 | DNTTIP2 |
| AMEX60DDU001016947 | AMEX60DDU001016947 |
| AMEX60DD008030 | UBE2H |
| AMEX60DD030896 | TMEM94 |
| AMEX60DD032717 | LOC115081973[nr]\|PBK[hs] |
| AMEX60DD031014 | STXBP4 |
| AMEX60DDU001015176 | UY3_00081[nr] |
| AMEX60DDU001027198 | AMEX60DDU001027198 |
| AMEX60DD037487 | GPC3 |

| | |
|---|---|
| AMEX60DD024088 | LOC110084490[nr]\|ABHD14B[hs] |
| AMEX60DDU001034963 | AMEX60DDU001034963 |
| AMEX60DD054275 | MTMR4 |
| AMEX60DD008946 | IRF6 |
| AMEX60DD054080 | NF1 |
| AMEX60DD055300 | AMEX60DD055300 |
| AMEX60DD038392 | GMDS |
| AMEX60DD010120 | AB205_0187090[nr]\|KRT12[hs] |
| AMEX60DDU001028811 | LOC111559200[nr] |
| AMEX60DD014895 | FLAD1 |
| AMEX60DD052284 | TUBGCP2 |
| AMEX60DDU001008850 | AMEX60DDU001008850 |
| AMEX60DD030317 | HMMR |
| AMEX60DD032546 | LOC115088259[nr]\|LDLRAP1[hs] |
| AMEX60DD024742 | PPP5C |
| AMEX60DD037337 | FMR1 |
| AMEX60DD015866 | LOC115075911[nr]\|VSIG10L[hs] |
| AMEX60DD032132 | AMEX60DD032132 |
| AMEX60DD019481 | LOC115472873[nr]\|DAB1[hs] |
| AMEX60DDU001023083 | P4HTM |
| AMEX60DDU001008630 | AMEX60DDU001008630 |
| AMEX60DDU001037634 | CRMP1 |
| AMEX60DDU001001987 | AMEX60DDU001001987 |
| AMEX60DD001213 | SNRNP200 |
| AMEX60DD042773 | AMEX60DD042773 |
| AMEX60DD043145 | FXN[nr] |
| AMEX60DD025451 | IQSEC2 |
| AMEX60DD031831 | AB205_0046470[nr]\|COL11A1[hs] |
| AMEX60DD014164 | LOC108698306[nr] |
| AMEX60DD017104 | AMEX60DD017104 |
| AMEX60DD003464 | FAM174B |
| AMEX60DD043781 | DGKQ |
| AMEX60DDU001018895 | AMEX60DDU001018895 |
| AMEX60DD032628 | RAB10 |
| AMEX60DD042484 | AMEX60DD042484 |
| AMEX60DDU001002596 | AMEX60DDU001002596 |
| AMEX60DD018536 | GLRX2 |
| AMEX60DD000440 | GUCD1 |
| AMEX60DDU001006148 | AB205_0060220[nr]\|ABCB5[hs] |
| AMEX60DDU001036400 | RTL1[hs] |
| AMEX60DD022139 | DBF4 |
| AMEX60DD023990 | AMEX60DD023990 |
| AMEX60DD002752 | RBP1 |
| AMEX60DD019461 | MYSM1 |
| AMEX60DD053448 | CDON |

| | |
|---|---|
| AMEX60DD020806 | NDUFB10 |
| AMEX60DD016909 | DR999_PMT12225[nr]\|PPDPF[hs] |
| AMEX60DDU001019888 | PARPI_0007353[nr] |
| AMEX60DD047554 | ATP1B1 |
| AMEX60DD035277 | AMEX60DD035277 |
| AMEX60DD005532 | GMEB1 |
| AMEX60DDU001035733 | CHRNA4[nr]\|CHRNA2[hs] |
| AMEX60DDU001033668 | AMEX60DDU001033668 |
| AMEX60DD008255 | VEZT |
| AMEX60DDU001017870 | AMEX60DDU001017870 |
| AMEX60DD021592 | PAXIP1 |
| AMEX60DD019238 | LOC101912214[nr]\|ACADM[hs] |
| AMEX60DDU001023835 | AMEX60DDU001023835 |
| AMEX60DD026047 | HSPA9 |
| AMEX60DD004783 | ZNF143 |
| AMEX60DD049175 | POSTN |
| AMEX60DD048288 | F10 |
| AMEX60DD043991 | LOC112109420[nr] |
| AMEX60DD022596 | ACP3[nr] |
| AMEX60DDU001022966 | AMEX60DDU001022966 |
| AMEX60DDU001038825 | LOC114645493[nr]\|FLJ45337[hs] |
| AMEX60DD046392 | LOC108796941[nr] |
| AMEX60DD018793 | SHLD1 |
| AMEX60DD018126 | AMEX60DD018126 |
| AMEX60DDU001021263 | AMEX60DDU001021263 |
| AMEX60DD021545 | NMRAL1 |
| AMEX60DD003217 | AMEX60DD003217 |
| AMEX60DD005316 | AMEX60DD005316 |
| AMEX60DDU001042145 | AMEX60DDU001042145 |
| AMEX60DD002497 | DUSP26[nr] |
| AMEX60DD011177 | AMEX60DD011177 |
| AMEX60DD004319 | MRPL21 |
| AMEX60DDU001009512 | AMEX60DDU001009512 |
| AMEX60DDU001033382 | AMEX60DDU001033382 |
| AMEX60DDU001028970 | AMEX60DDU001028970 |
| AMEX60DD009793 | PSME3.L[nr]\|PSME3[hs] |
| AMEX60DDU001009351 | AMEX60DDU001009351 |
| AMEX60DD055882 | AMEX60DD055882 |
| AMEX60DD021658 | ESYT2 |
| AMEX60DD012590 | SPEN[nr] |
| AMEX60DD026275 | LOC115463231[nr]\|ZNF182[hs] |
| AMEX60DDU001020622 | AMEX60DDU001020622 |
| AMEX60DDU001040924 | LOC106555376[nr] |
| AMEX60DDU001037896 | AMEX60DDU001037896 |
| AMEX60DD037768 | TAF7L[nr] |

| | |
| --- | --- |
| AMEX60DD012274 | AB205_0101280[nr]\|ZNF629[hs] |
| AMEX60DD034152 | DR999_PMT02150[nr]\|C6ORF61[hs] |
| AMEX60DD023905 | TMF1[nr]\|EOGT[hs] |
| AMEX60DDU001038744 | AMEX60DDU001038744 |
| AMEX60DD038888 | LOC112108759[nr] |
| AMEX60DD032782 | FZD3 |
| AMEX60DD025000 | PC |
| AMEX60DD036378 | BTBD9 |
| AMEX60DD045917 | MAN2B2 |
| AMEX60DD008964 | CD34 |
| AMEX60DD028687 | LOC103362693[nr] |
| AMEX60DD027156 | CSNK2A1 |
| AMEX60DD013008 | AMEX60DD013008 |
| AMEX60DDU001030133 | AMEX60DDU001030133 |
| AMEX60DDU001017631 | AMEX60DDU001017631 |
| AMEX60DD027874 | PRR7 |
| AMEX60DD011888 | SMOC1 |
| AMEX60DD021695 | AMEX60DD021695 |
| AMEX60DD014968 | LOC101936538[nr] |
| AMEX60DD029791 | B4GALNT1 |
| AMEX60DD041590 | UBAP1 |
| AMEX60DD031740 | ADGRL1 |
| AMEX60DD019352 | DNAJC6 |
| AMEX60DDU001016567 | AMEX60DDU001016567 |
| AMEX60DDU001005067 | AMEX60DDU001005067 |
| AMEX60DD034582 | LOC101951403[nr]\|PRDM9[hs] |
| AMEX60DD053198 | FAM160B1 |
| AMEX60DD034106 | LOC102562031[nr]\|HSF2[hs] |
| AMEX60DDU001003958 | AMEX60DDU001003958 |
| AMEX60DDU001016500 | AMEX60DDU001016500 |
| AMEX60DD003188 | P3H2[hs] |
| AMEX60DDU001009738 | ZNF300[nr]\|ZNF268[hs] |
| AMEX60DDU001017560 | AMEX60DDU001017560 |
| AMEX60DD040009 | CHMP4C |
| AMEX60DDU001022311 | AMEX60DDU001022311 |
| AMEX60DDU001010678 | LOC106703295[nr] |
| AMEX60DDU001032590 | AMEX60DDU001032590 |
| AMEX60DD055487 | AMEX60DD055487 |
| AMEX60DD007812 | LOC108705026[nr]\|KCNC2[hs] |
| AMEX60DDU001035947 | LOC113651445[nr] |
| AMEX60DD041479 | LOC115081469[nr]\|VN2R1P[hs] |
| AMEX60DDU001014582 | AMEX60DDU001014582 |
| AMEX60DDU001009726 | LOC103211292[nr]\|ZNF300[hs] |
| AMEX60DD025915 | GRAP |
| AMEX60DD019831 | VWC2L.2.S[nr]\|VWC2L[hs] |

| | |
|---|---|
| AMEX60DD052889 | OGA |
| AMEX60DD024735 | PSMB7.S[nr]\|PSMB7[hs] |
| AMEX60DD034126 | TBC1D32 |
| AMEX60DD001979 | AMEX60DD001979 |
| AMEX60DD000030 | PARPI_0006348[nr] |
| AMEX60DD024027 | LOC101936505[nr]\|HDHD5[hs] |
| AMEX60DD038873 | PDCD6 |
| AMEX60DDU001041987 | LOC116045588[nr] |
| AMEX60DD003267 | AMEX60DD003267 |
| AMEX60DD053592 | AMEX60DD053592 |
| AMEX60DD050983 | AMEX60DD050983 |
| AMEX60DD039269 | AMEX60DD039269 |
| AMEX60DD006624 | AMEX60DD006624 |
| AMEX60DDU001020508 | AMEX60DDU001020508 |
| AMEX60DD000067 | RIMBP2 |
| AMEX60DD031085 | LOC102463999[nr]\|SAMD9[hs] |
| AMEX60DDU001014204 | AMEX60DDU001014204 |
| AMEX60DD039028 | LOC102932517[nr] |
| AMEX60DD029595 | AGAP2[nr] |
| AMEX60DD011753 | TEDC1 |
| AMEX60DDU001010278 | MCTS1 |
| AMEX60DD010273 | PLXDC1 |
| AMEX60DDU001011887 | LOC115815443[nr] |
| AMEX60DDU001001847 | LOC114430585[nr] |
| AMEX60DDU001033096 | AMEX60DDU001033096 |
| AMEX60DD045509 | AMEX60DD045509 |
| AMEX60DDU001030501 | AMEX60DDU001030501 |
| AMEX60DD055493 | ARL4C |
| AMEX60DD011431 | GLRX5 |
| AMEX60DD024606 | BLVRB |
| AMEX60DD019529 | PARS2 |
| AMEX60DD035335 | CNST |
| AMEX60DD055715 | STK39 |
| AMEX60DDU001012552 | AMEX60DDU001012552 |
| AMEX60DD047674 | LOC115092601[nr]\|DYNLT3[hs] |
| AMEX60DD054113 | SYNRG |
| AMEX60DDU001009274 | TWNK |
| AMEX60DD044806 | NAA15 |
| AMEX60DD016831 | MEF2D |
| AMEX60DD000844 | AMEX60DD000844 |
| AMEX60DD026670 | LOC114019543[nr]\|CLEC2L[hs] |
| AMEX60DD025436 | AMEX60DD025436 |
| AMEX60DD024991 | ACTN3 |
| AMEX60DDU001019572 | AMEX60DDU001019572 |
| AMEX60DD055426 | MREG |

| | |
|---|---|
| AMEX60DD050066 | DNHD1 |
| AMEX60DDU001026994 | AMEX60DDU001026994 |
| AMEX60DDU001012500 | AMEX60DDU001012500 |
| AMEX60DD029921 | LOC112545658[nr] |
| AMEX60DD056634 | LOC102932778[nr]\|ZNF551[hs] |
| AMEX60DD030578 | SHISA6 |
| AMEX60DD002692 | AMEX60DD002692 |
| AMEX60DDU001006186 | AMEX60DDU001006186 |
| AMEX60DD053886 | N/A |
| AMEX60DD039759 | FAM110B |
| AMEX60DD010360 | SH3BP5L |
| AMEX60DD021469 | TVP23A |
| AMEX60DD032489 | AMEX60DD032489 |
| AMEX60DD036242 | LOC115086742[nr]\|CAPN14[hs] |
| AMEX60DD045186 | AMEX60DD045186 |
| AMEX60DDU001006895 | AMEX60DDU001006895 |
| AMEX60DD040418 | LOC115480161[nr]\|ZHX2[hs] |
| AMEX60DD050299 | AMEX60DD050299 |
| AMEX60DD015399 | AMEX60DD015399 |
| AMEX60DD051261 | DVL1 |
| AMEX60DD012543 | RCAN3 |
| AMEX60DD024143 | LOC101935159[nr]\|ZNF845[hs] |
| AMEX60DDU001015449 | AMEX60DDU001015449 |
| AMEX60DD046739 | VANGL1 |
| AMEX60DDU001024103 | AMEX60DDU001024103 |
| AMEX60DD001392 | TGFA |
| AMEX60DDU001006452 | AMEX60DDU001006452 |
| AMEX60DD020178 | LOC108802774[nr]\|ZNF268[hs] |
| AMEX60DDU001029160 | AMEX60DDU001029160 |
| AMEX60DDU001016741 | AMEX60DDU001016741 |
| AMEX60DDU001023722 | AB205_0055180[nr] |
| AMEX60DD012584 | SPEN[nr] |
| AMEX60DD054311 | CHCHD2 |
| AMEX60DDU001038274 | AMEX60DDU001038274 |
| AMEX60DD051775 | LOC115655341[nr] |
| AMEX60DDU001020058 | AMEX60DDU001020058 |
| AMEX60DD017155 | LOC106096529[nr] |
| AMEX60DD007695 | AMEX60DD007695 |
| AMEX60DD050565 | APEX1[nr] |
| AMEX60DD003344 | BN2614_LOCUS2[nr]\|RCCD1[hs] |
| AMEX60DD054851 | AMEX60DD054851 |
| AMEX60DDU001011512 | AMEX60DDU001011512 |
| AMEX60DDU001005590 | LOC111946802[nr] |
| AMEX60DD031858 | EIF3G |
| AMEX60DDU001020772 | AMEX60DDU001020772 |

| | |
| --- | --- |
| AMEX60DD054581 | LOC115456709[nr]\|KIAA0753[hs] |
| AMEX60DD014719 | RPRD2 |
| AMEX60DD014772 | CDC42SE1 |
| AMEX60DDU001004393 | AMEX60DDU001004393 |
| AMEX60DD011987 | LOC100189574[nr] |
| AMEX60DDU001008650 | AMEX60DDU001008650 |
| AMEX60DD047832 | LONRF2 |
| AMEX60DD042506 | EOD39_14333[nr] |
| AMEX60DDU001037181 | NMS[nr] |
| AMEX60DDU001013824 | AMEX60DDU001013824 |
| AMEX60DDU001004186 | AMEX60DDU001004186 |
| AMEX60DD032065 | IER2 |
| AMEX60DD012625 | AMEX60DD012625 |
| AMEX60DD015704 | AMEX60DD015704 |
| AMEX60DD015735 | AMEX60DD015735 |
| AMEX60DD015501 | CCDC113.L[nr]\|CCDC113[hs] |
| AMEX60DD049932 | LOC115468272[nr] |
| AMEX60DD005042 | LTO1 |
| AMEX60DD026634 | AMEX60DD026634 |
| AMEX60DD011670 | LOC111188412[nr]\|CALM1[hs] |
| AMEX60DDU001033582 | AMEX60DDU001033582 |
| AMEX60DD036703 | LOC100851938[nr] |
| AMEX60DD012076 | PAPLN |
| AMEX60DDU001026384 | AMEX60DDU001026384 |
| AMEX60DD017434 | PPP1R12C |
| AMEX60DD025587 | L1CAM |
| AMEX60DDU001009468 | AMEX60DDU001009468 |
| AMEX60DD008614 | PHLDA3 |
| AMEX60DD039662 | MCM4 |
| AMEX60DD036353 | LOC106702273[nr]\|ENV[hs] |
| AMEX60DD004130 | AMEX60DD004130 |
| AMEX60DDU001026484 | D9C73_028176[nr] |
| AMEX60DDU001011630 | DUSP4 |
| AMEX60DD044824 | AMEX60DD044824 |
| AMEX60DD015460 | COQ9 |
| AMEX60DD028353 | MAZ |
| AMEX60DD052566 | KIF20B |
| AMEX60DD018777 | N/A |
| AMEX60DDU001005561 | AMEX60DDU001005561 |
| AMEX60DD043754 | AMEX60DD043754 |
| AMEX60DDU001033333 | LOC106703295[nr] |
| AMEX60DD053857 | HINFP |
| AMEX60DDU001014682 | LOC112543511[nr] |
| AMEX60DD000180 | ANKLE2 |
| AMEX60DD055830 | AB205_0089660[nr] |

| | |
|---|---|
| AMEX60DD031554 | LOC114018226[nr]\|ZNF19[hs] |
| AMEX60DD015566 | RANBP10 |
| AMEX60DDU001035498 | AMEX60DDU001035498 |
| AMEX60DD004635 | LOC115458644[nr]\|TRIM56[hs] |
| AMEX60DD049781 | RAB6A |
| AMEX60DD055178 | SLC40A1 |
| AMEX60DD006431 | CIB84_002661[nr]\|SCUBE1[hs] |
| AMEX60DD038846 | LOC108698892[nr]\|ERV3-2[hs] |
| AMEX60DD044813 | PGRMC2 |
| AMEX60DD005164 | AMEX60DD005164 |
| AMEX60DD012128 | LOC109070705[nr] |
| AMEX60DD043492 | DUSP4 |
| AMEX60DD001736 | PRKCI |
| AMEX60DDU001028468 | LOC104942223[nr] |
| AMEX60DDU001007389 | AMEX60DDU001007389 |
| AMEX60DD029238 | AMEX60DD029238 |
| AMEX60DD027793 | DNTS_004879[nr]\|CPLX2[hs] |
| AMEX60DD046969 | NAA50 |
| AMEX60DD006289 | LOC115470720[nr] |
| AMEX60DD023996 | LOC108704014[nr] |
| AMEX60DDU001000066 | AMEX60DDU001000066 |
| AMEX60DDU001003188 | AMEX60DDU001003188 |
| AMEX60DD017015 | CYB5B.L[nr]\|CYB5B[hs] |
| AMEX60DDU001007164 | AMEX60DDU001007164 |
| AMEX60DD043552 | AMEX60DD043552 |
| AMEX60DD027796 | THOC3 |
| AMEX60DDU001015723 | LOC104477391[nr]\|LTBP1[hs] |
| AMEX60DDU001010192 | AMEX60DDU001010192 |
| AMEX60DD022001 | AMEX60DD022001 |
| AMEX60DDU001034566 | AMEX60DDU001034566 |
| AMEX60DD006909 | ERC1 |
| AMEX60DD004201 | AMEX60DD004201 |
| AMEX60DD018950 | AMEX60DD018950 |
| AMEX60DD050370 | EXOSC2[nr] |
| AMEX60DD033575 | SMAP1 |
| AMEX60DD034501 | ARV1 |
| AMEX60DD016757 | AMEX60DD016757 |
| AMEX60DD018011 | AMEX60DD018011 |
| AMEX60DDU001024361 | N/A |
| AMEX60DD035621 | LGALSL |
| AMEX60DD000253 | SNAP29 |
| AMEX60DD029071 | MATR3 |
| AMEX60DD055068 | CREB1 |
| AMEX60DDU001029093 | AMEX60DDU001029093 |
| AMEX60DD006361 | NELL2 |

| | |
|---|---|
| AMEX60DD036991 | LOC506251[nr]\|RPL8[hs] |
| AMEX60DD053101 | SHOC2 |
| AMEX60DD029040 | AMEX60DD029040 |
| AMEX60DD019534 | ACOT11 |
| AMEX60DD036484 | LOC111609900[nr] |
| AMEX60DDU001007165 | AMEX60DDU001007165 |
| AMEX60DD047981 | PPEF1[nr]\|PPEF2[hs] |
| AMEX60DD009864 | EFTUD2 |
| AMEX60DD038507 | AMEX60DD038507 |
| AMEX60DD040824 | AMEX60DD040824 |
| AMEX60DD009020 | NUCKS1 |
| AMEX60DD032607 | TMEM214 |
| AMEX60DDU001011864 | AMEX60DDU001011864 |
| AMEX60DD002230 | STK25 |
| AMEX60DD044286 | AMEX60DD044286 |
| AMEX60DD036926 | FAM155B[nr] |
| AMEX60DD036343 | MOCS1 |
| AMEX60DD015944 | DDX46 |
| AMEX60DD050320 | WDR3[nr] |
| AMEX60DD003845 | TRIP4 |
| AMEX60DD052982 | SFXN2 |
| AMEX60DD014150 | REX1BD |
| AMEX60DD019105 | AMEX60DD019105 |
| AMEX60DD019533 | FAM151A |
| AMEX60DD006631 | CWF19L1 |
| AMEX60DDU001029818 | LOC115777598[nr]\|ZBED5[hs] |
| AMEX60DD017268 | MTHFSD |
| AMEX60DD049767 | AMEX60DD049767 |
| AMEX60DD044275 | ROHU_000406[nr] |
| AMEX60DD014217 | ASZ78_010600[nr]\|KDM4B[hs] |
| AMEX60DD045571 | DCUN1D4 |
| AMEX60DDU001000434 | AMEX60DDU001000434 |
| AMEX60DD000976 | NF2 |
| AMEX60DDU001013366 | AMEX60DDU001013366 |
| AMEX60DD046871 | AMEX60DD046871 |
| AMEX60DD010450 | AMEX60DD010450 |
| AMEX60DD004841 | BTBD10 |
| AMEX60DDU001003029 | AMEX60DDU001003029 |
| AMEX60DDU001032901 | AMEX60DDU001032901 |
| AMEX60DD035188 | FMN2 |
| AMEX60DD023598 | CNTN4 |
| AMEX60DDU001016868 | AMEX60DDU001016868 |
| AMEX60DD046013 | HAUS3 |
| AMEX60DD011375 | ITPK1[hs] |
| AMEX60DDU001024878 | LOC113014514[nr] |

| | |
|---|---|
| AMEX60DD030878 | AMEX60DD030878 |
| AMEX60DDU001028886 | AMEX60DDU001028886 |
| AMEX60DD035886 | AMEX60DD035886 |
| AMEX60DDU001013276 | AMEX60DDU001013276 |
| AMEX60DDU001030582 | ROHU_019343[nr]\|ENV[hs] |
| AMEX60DD026474 | LOC114645960[nr] |
| AMEX60DD049755 | MAP6[nr] |
| AMEX60DD005492 | MECR[nr] |
| AMEX60DD005482 | AMEX60DD005482 |
| AMEX60DDU001000744 | GNAS |
| AMEX60DD000073 | AMEX60DD000073 |
| AMEX60DD012785 | LOC115078866[nr] |
| AMEX60DDU001034786 | AMEX60DDU001034786 |
| AMEX60DD015733 | TOMM40L |
| AMEX60DD010528 | ZBTB12 |
| AMEX60DD035284 | ADSS2 |
| AMEX60DD045295 | SCRG1 |
| AMEX60DD051859 | MYOZ1 |
| AMEX60DDU001004634 | AMEX60DDU001004634 |
| AMEX60DD003755 | LOC102059433[nr] |
| AMEX60DD052874 | LDB1.L[nr]\|LDB1[hs] |
| AMEX60DD049417 | C11ORF65 |
| AMEX60DD029836 | LOC109095717[nr]\|RTL1[hs] |
| AMEX60DD022647 | NGLY1 |
| AMEX60DD008025 | NRF1 |
| AMEX60DD048555 | PNPLA4 |
| AMEX60DD033281 | AMEX60DD033281 |
| AMEX60DDU001003710 | AMEX60DDU001003710 |
| AMEX60DD037974 | MLH1 |
| AMEX60DDU001038772 | AMEX60DDU001038772 |
| AMEX60DD051327 | FAAP20[nr] |
| AMEX60DD009818 | RND2 |
| AMEX60DD052589 | FGFBP3 |
| AMEX60DD030829 | AMEX60DD030829 |
| AMEX60DDU001025977 | AMEX60DDU001025977 |
| AMEX60DD047121 | ABCG1 |
| AMEX60DDU001005943 | CLHC1 |
| AMEX60DD005906 | LOC106702273[nr]\|LOC105377641[hs] |
| AMEX60DD052618 | LOC115470114[nr]\|FRA10AC1[hs] |
| AMEX60DD041878 | BRIX1.S[nr]\|BRIX1[hs] |
| AMEX60DD036706 | PRDM9[nr]\|ZNF157[hs] |
| AMEX60DD018966 | MIGA1 |
| AMEX60DDU001028377 | AMEX60DDU001028377 |
| AMEX60DD024896 | DR999_PMT17905[nr]\|EML2[hs] |
| AMEX60DD029938 | AMEX60DD029938 |

| | |
|---|---|
| AMEX60DDU001005207 | AMEX60DDU001005207 |
| AMEX60DD014728 | ENSA |
| AMEX60DD047183 | AMEX60DD047183 |
| AMEX60DDU001001239 | AMEX60DDU001001239 |
| AMEX60DD013366 | ACHE |
| AMEX60DD024148 | EMC3 |
| AMEX60DDU001030086 | AMEX60DDU001030086 |
| AMEX60DDU001021939 | AMEX60DDU001021939 |
| AMEX60DD000210 | GALNT9 |
| AMEX60DD038290 | LOC115085047[nr]\|FARS2[hs] |
| AMEX60DD011357 | LOC115089731[nr] |
| AMEX60DDU001037959 | AMEX60DDU001037959 |
| AMEX60DD024866 | CD3EAP[nr]\|POLR1G[hs] |
| AMEX60DDU001041698 | LOC115815443[nr]\|RTL1[hs] |
| AMEX60DDU001009070 | LOC109111278[nr] |
| AMEX60DD046861 | GDAP2 |
| AMEX60DDU001036177 | AMEX60DDU001036177 |
| AMEX60DD049952 | LOC112546789[nr] |
| AMEX60DD045672 | TMEM156[nr] |
| AMEX60DD035790 | AMEX60DD035790 |
| AMEX60DD027949 | TGFB1I1 |
| AMEX60DD045889 | AMEX60DD045889 |
| AMEX60DDU001020303 | AMEX60DDU001020303 |
| AMEX60DD004555 | B4GALNT4 |
| AMEX60DDU001025118 | AMEX60DDU001025118 |
| AMEX60DD012138 | FAM98B |
| AMEX60DD030534 | GSG1L2[nr]\|GSG1L[hs] |
| AMEX60DD056603 | LOC111191506[nr]\|ZNF658[hs] |
| AMEX60DD047142 | LOC115658460[nr] |
| AMEX60DDU001010058 | AMEX60DDU001010058 |
| AMEX60DD028436 | DR999_PMT12312[nr]\|RBL1[hs] |
| AMEX60DDU001001322 | AMEX60DDU001001322 |
| AMEX60DD032378 | EXTL3 |
| AMEX60DD039036 | ABITRAM |
| AMEX60DD005079 | FBXO3[hs] |
| AMEX60DD037195 | LOC112547415[nr] |
| AMEX60DD002821 | GFRA2 |
| AMEX60DDU001000524 | AMEX60DDU001000524 |
| AMEX60DDU001000739 | AMEX60DDU001000739 |
| AMEX60DD043568 | AMEX60DD043568 |
| AMEX60DD029455 | PDE1B |
| AMEX60DD044875 | LOC112115754[nr]\|CETN2[hs] |
| AMEX60DDU001032288 | AMEX60DDU001032288 |
| AMEX60DD037514 | DOCK11 |
| AMEX60DDU001001796 | AMEX60DDU001001796 |

| | |
| --- | --- |
| AMEX60DD034357 | AMEX60DD034357 |
| AMEX60DD049601 | MED17 |
| AMEX60DD005911 | THRAP3 |
| AMEX60DDU001009296 | DDX51 |
| AMEX60DDU001019248 | AMEX60DDU001019248 |
| AMEX60DDU001016337 | AMEX60DDU001016337 |
| AMEX60DD003971 | SCAMP5 |
| AMEX60DD041971 | C7[nr] |
| AMEX60DD011827 | AMEX60DD011827 |
| AMEX60DD017800 | SRSF7 |
| AMEX60DDU001012164 | AMEX60DDU001012164 |
| AMEX60DD000643 | KDM2B |
| AMEX60DD053731 | AMEX60DD053731 |
| AMEX60DDU001030549 | AMEX60DDU001030549 |
| AMEX60DDU001033484 | AMEX60DDU001033484 |
| AMEX60DD045639 | AMEX60DD045639 |
| AMEX60DDU001027331 | AMEX60DDU001027331 |
| AMEX60DD018620 | RNASEL[nr] |
| AMEX60DD012229 | NFKBIA |
| AMEX60DD028391 | LOC115094217[nr] |
| AMEX60DD010532 | EHMT2 |
| AMEX60DD009207 | LOC112435902[nr] |
| AMEX60DD003999 | VPS13C |
| AMEX60DD035311 | PRDM9[nr]\|ZNF300[hs] |
| AMEX60DDU001035716 | AMEX60DDU001035716 |
| AMEX60DD022549 | AKAP4 |
| AMEX60DD050646 | PARPI_0027649[nr] |
| AMEX60DD055273 | LOC105357518[nr] |
| AMEX60DD052402 | MTG1 |
| AMEX60DD052868 | LCOR |
| AMEX60DDU001039895 | MYDGF[nr] |
| AMEX60DD051667 | AMEX60DD051667 |
| AMEX60DD012234 | BRMS1L |
| AMEX60DD050756 | GPR21 |
| AMEX60DD038495 | DEK.L[nr] |
| AMEX60DD031543 | LOC115094348[nr] |
| AMEX60DD015616 | ZNRF1 |
| AMEX60DD048785 | NDFIP2 |
| AMEX60DD029057 | AMEX60DD029057 |
| AMEX60DD036912 | LOC115163785[nr]\|CLIC6[hs] |
| AMEX60DD012769 | LOC115078783[nr]\|SAT2[hs] |
| AMEX60DD022101 | STAM |
| AMEX60DDU001036062 | LOC114443000[nr] |
| AMEX60DDU001022635 | LOC110076217[nr] |
| AMEX60DD055833 | GSONMT00022338001[nr] |

| | |
|---|---|
| AMEX60DD017321 | CYTH1[nr]\|CYTH2[hs] |
| AMEX60DD005526 | LOC115480562[nr]\|DCBLD1[hs] |
| AMEX60DDU001040429 | LOC115572203[nr] |
| AMEX60DDU001023209 | AMEX60DDU001023209 |
| AMEX60DD038472 | CDKAL1 |
| AMEX60DDU001034349 | AMEX60DDU001034349 |
| AMEX60DDU001041110 | LOC112545447[nr] |
| AMEX60DDU001026457 | LOC115084588[nr] |
| AMEX60DDU001038537 | AMEX60DDU001038537 |
| AMEX60DDU001018987 | AMEX60DDU001018987 |
| AMEX60DD045736 | TBC1D19 |
| AMEX60DD010342 | DUI87_17252[nr] |
| AMEX60DD002775 | PHYHIP |
| AMEX60DDU001014321 | FD754_004703[nr] |
| AMEX60DDU001021505 | AMEX60DDU001021505 |
| AMEX60DD056260 | AAMP |
| AMEX60DD045273 | BUD31.L[nr]\|BUD31[hs] |
| AMEX60DDU001008849 | AMEX60DDU001008849 |
| AMEX60DD046623 | AMEX60DD046623 |
| AMEX60DD020293 | DR999_PMT14185[nr] |
| AMEX60DD035566 | IYD |
| AMEX60DDU001022406 | AMEX60DDU001022406 |
| AMEX60DD020290 | AMEX60DD020290 |
| AMEX60DD013638 | POLRMT.L[nr]\|POLRMT[hs] |
| AMEX60DD056048 | PARP9 |
| AMEX60DDU001015361 | AMEX60DDU001015361 |
| AMEX60DDU001039074 | PARPI_0026567[nr] |
| AMEX60DD025086 | ROHU_019343[nr] |
| AMEX60DD015545 | ST3GAL2 |
| AMEX60DDU001005896 | AMEX60DDU001005896 |
| AMEX60DDU001033823 | AMEX60DDU001033823 |
| AMEX60DD008865 | RSBN1 |
| AMEX60DD054933 | LOC113574951[nr] |
| AMEX60DD040863 | LOC114789697[nr]\|ZNF544[hs] |
| AMEX60DD019195 | VAV3 |
| AMEX60DD024016 | MKRN2OS[nr] |
| AMEX60DDU001016030 | CCDC115 |
| AMEX60DD018218 | CENPL |
| AMEX60DD029471 | LOC102367675[nr]\|CHN1[hs] |
| AMEX60DD031762 | AMEX60DD031762 |
| AMEX60DD033874 | AMEX60DD033874 |
| AMEX60DDU001009568 | AMEX60DDU001009568 |
| AMEX60DD051856 | AMEX60DD051856 |
| AMEX60DD017307 | DKKL1[nr]\|DKK3[hs] |
| AMEX60DD000527 | DR999_PMT12737[nr] |

| | |
| --- | --- |
| AMEX60DD003053 | PDE6D[nr] |
| AMEX60DDU001032606 | AMEX60DDU001032606 |
| AMEX60DDU001010626 | NOL7 |
| AMEX60DD005138 | GCN1[nr]\|RPLP0[hs] |
| AMEX60DDU001018141 | AMEX60DDU001018141 |
| AMEX60DD027797 | SIMC1 |
| AMEX60DD010392 | AMEX60DD010392 |
| AMEX60DDU001026735 | MACROD1 |
| AMEX60DD018788 | AMEX60DD018788 |
| AMEX60DDU001034645 | AMEX60DDU001034645 |
| AMEX60DD035728 | TMX4 |
| AMEX60DDU001000855 | NPEPL1 |
| AMEX60DD010594 | LOC115466227[nr]\|RGS3[hs] |
| AMEX60DD002838 | PPP3CC |
| AMEX60DD012335 | AMEX60DD012335 |
| AMEX60DD035833 | OTOR |
| AMEX60DDU001010413 | AMEX60DDU001010413 |
| AMEX60DD054987 | LYPA_23C007832[nr]\|SUMO1[hs] |
| AMEX60DD006764 | ITPR2 |
| AMEX60DD038625 | LOC115097463[nr] |
| AMEX60DDU001028607 | LOC115088534[nr] |
| AMEX60DD015853 | AMEX60DD015853 |
| AMEX60DD030256 | LOC115656387[nr]\|PCDHA11[hs] |
| AMEX60DD012131 | SCG5 |
| AMEX60DD049675 | ANKRD42 |
| AMEX60DD042354 | F2RL2 |
| AMEX60DD032071 | CACNA1A |
| AMEX60DD025042 | CUNH11ORF68[nr]\|C11ORF68[hs] |
| AMEX60DDU001003738 | AMEX60DDU001003738 |
| AMEX60DD027421 | KCNG1 |
| AMEX60DDU001037741 | AMEX60DDU001037741 |
| AMEX60DDU001006831 | AMEX60DDU001006831 |
| AMEX60DD050372 | ABL1 |
| AMEX60DD051640 | SCD[nr]\|SCD5[hs] |
| AMEX60DD029158 | ADAT3 |
| AMEX60DD005892 | AMEX60DD005892 |
| AMEX60DD032224 | VMD2[nr] |
| AMEX60DD028400 | CORO1A |
| AMEX60DDU001031249 | AMEX60DDU001031249 |
| AMEX60DD055806 | DAPL1.L[nr]\|DAPL1[hs] |
| AMEX60DD038235 | LOC112117085[nr]\|FIGNL1[hs] |
| AMEX60DD002651 | IWS1 |
| AMEX60DD050831 | ATP6V1G1 |
| AMEX60DD034279 | LOC115458147[nr]\|ZNF7[hs] |
| AMEX60DD012825 | MEPCE |

| | |
| --- | --- |
| AMEX60DD010618 | AMEX60DD010618 |
| AMEX60DD004089 | RNF111 |
| AMEX60DDU001031512 | AMEX60DDU001031512 |
| AMEX60DDU001017634 | LOC115078152[nr] |
| AMEX60DDU001005971 | AMEX60DDU001005971 |
| AMEX60DD049303 | AMEX60DD049303 |
| AMEX60DD018076 | PAFAH1B3[nr]\|PAFAH1B2[hs] |
| AMEX60DD036541 | KLC4[nr]\|KLC1[hs] |
| AMEX60DD039134 | PARPI_0007491[nr]\|NETO1[hs] |
| AMEX60DD034207 | AMEX60DD034207 |
| AMEX60DDU001027341 | AMEX60DDU001027341 |
| AMEX60DD048037 | DPH3 |
| AMEX60DD050110 | SMPD1 |
| AMEX60DD006635 | BPHL |
| AMEX60DD017040 | GAS8 |
| AMEX60DDU001002779 | AMEX60DDU001002779 |
| AMEX60DDU001019124 | AMEX60DDU001019124 |
| AMEX60DD014215 | PTPRS |
| AMEX60DDU001014187 | LOC112543511[nr] |
| AMEX60DDU001031268 | AMEX60DDU001031268 |
| AMEX60DDU001011387 | AMEX60DDU001011387 |
| AMEX60DDU001007196 | AMEX60DDU001007196 |
| AMEX60DD029291 | TMEM184B |
| AMEX60DD002074 | HSP70[nr]\|HSPA8[hs] |
| AMEX60DDU001015683 | AMEX60DDU001015683 |
| AMEX60DD039499 | RBBP8 |
| AMEX60DD043631 | AMEX60DD043631 |
| AMEX60DD028489 | LOC108704180[nr] |
| AMEX60DD048489 | DR999_PMT06637[nr]\|CNKSR2[hs] |
| AMEX60DDU001006389 | LOC112842401[nr]\|ENV[hs] |
| AMEX60DD012562 | Y1Q_0019588[nr] |
| AMEX60DDU001007028 | AMEX60DDU001007028 |
| AMEX60DD050689 | NOTCH-1[nr]\|NOTCH1[hs] |
| AMEX60DDU001009002 | LOC103278169[nr] |
| AMEX60DD031258 | LOC115459209[nr]\|FAM104A[hs] |
| AMEX60DD010390 | AMEX60DD010390 |
| AMEX60DDU001005938 | AMEX60DDU001005938 |
| AMEX60DD011726 | POLE2 |
| AMEX60DDU001002589 | LOC108713802[nr] |
| AMEX60DD016604 | PHKB |
| AMEX60DD012080 | RBM25 |
| AMEX60DDU001010855 | AMEX60DDU001010855 |
| AMEX60DDU001027634 | AMEX60DDU001027634 |
| AMEX60DD000763 | KCTD10 |
| AMEX60DDU001020453 | POL[nr]\|PEG10[hs] |

| | |
|---|---|
| AMEX60DDU001032561 | AMEX60DDU001032561 |
| AMEX60DD023253 | LOC115091186[nr]\|NUAK1[hs] |
| AMEX60DD007285 | ALDH3B1 |
| AMEX60DD048238 | RPS6KA3 |
| AMEX60DD003800 | LOC115457699[nr] |
| AMEX60DD014887 | AMEX60DD014887 |
| AMEX60DD018014 | AMEX60DD018014 |
| AMEX60DDU001036449 | AMEX60DDU001036449 |
| AMEX60DD050651 | UBAC1 |
| AMEX60DDU001026292 | LOC114440735[nr] |
| AMEX60DD046444 | IDH3B |
| AMEX60DD019424 | PSMA4 |
| AMEX60DD018357 | MYOC[nr] |
| AMEX60DD010418 | LOC115468278[nr]\|TRIM39-RPP21[hs] |
| AMEX60DDU001021323 | LOC568735[nr] |
| AMEX60DDU001022476 | AMEX60DDU001022476 |
| AMEX60DD030994 | LOC103777858[nr]\|SPAG9[hs] |
| AMEX60DD014974 | E1301_TTI005140[nr] |
| AMEX60DDU001041174 | AMEX60DDU001041174 |
| AMEX60DD008095 | LOC115657965[nr]\|TUBA1C[hs] |
| AMEX60DDU001025427 | AMEX60DDU001025427 |
| AMEX60DD017849 | AMEX60DD017849 |
| AMEX60DDU001009331 | AMEX60DDU001009331 |
| AMEX60DD003717 | LOC115460646[nr]\|TMOD2[hs] |
| AMEX60DDU001015987 | AMEX60DDU001015987 |
| AMEX60DD004830 | MICAL2[nr]\|MICALCL[hs] |
| AMEX60DD039033 | ROHU_019343[nr]\|ENV[hs] |
| AMEX60DDU001022813 | AMEX60DDU001022813 |
| AMEX60DDU001038135 | AMEX60DDU001038135 |
| AMEX60DD026764 | PHB2 |
| AMEX60DDU001033966 | AMEX60DDU001033966 |
| AMEX60DDU001000645 | DR999_PMT11934[nr]\|DACT1[hs] |
| AMEX60DDU001005797 | AMEX60DDU001005797 |
| AMEX60DD033730 | AMEX60DD033730 |
| AMEX60DDU001009977 | LOC112115742[nr]\|ZNF570[hs] |
| AMEX60DDU001041294 | E1301_TTI005140[nr] |
| AMEX60DD006584 | AMEX60DD006584 |
| AMEX60DD036617 | PRDM9[nr]\|ZNF432[hs] |
| AMEX60DD034617 | LOC115648873[nr] |
| AMEX60DD056165 | LOC114595149[nr] |
| AMEX60DD055834 | LOC115381268[nr] |
| AMEX60DDU001010185 | AMEX60DDU001010185 |
| AMEX60DD049549 | AMOTL1 |
| AMEX60DD019576 | LRP8 |
| AMEX60DD019558 | NDC1 |

| | |
|---|---|
| AMEX60DDU001015901 | AMEX60DDU001015901 |
| AMEX60DD024814 | LOC102564251[nr]\|CYP2C19[hs] |
| AMEX60DD039881 | TRAM1 |
| AMEX60DD021229 | LOC113637098[nr]\|PVALB[hs] |
| AMEX60DD039769 | AMEX60DD039769 |
| AMEX60DD033899 | LOC103285721[nr] |
| AMEX60DDU001039916 | AMEX60DDU001039916 |
| AMEX60DDU001035597 | AMEX60DDU001035597 |
| AMEX60DDU001004591 | AMEX60DDU001004591 |
| AMEX60DD011570 | PNN |
| AMEX60DD021133 | MDA_GLEAN10020126[nr]\|TUBA3C[hs] |
| AMEX60DD014466 | AMEX60DD014466 |
| AMEX60DD016404 | AMEX60DD016404 |
| AMEX60DD019535 | AMEX60DD019535 |
| AMEX60DD015998 | AMEX60DD015998 |
| AMEX60DDU001025906 | AMEX60DDU001025906 |
| AMEX60DD003033 | AMEX60DD003033 |
| AMEX60DD020153 | LOC101613752[nr]\|ZKSCAN8[hs] |
| AMEX60DD040955 | AMEX60DD040955 |
| AMEX60DD025851 | KDELR2 |
| AMEX60DD036620 | AMEX60DD036620 |
| AMEX60DD011981 | FKBP3 |
| AMEX60DDU001025639 | AMEX60DDU001025639 |
| AMEX60DD043995 | LOC115089283[nr]\|ADH5[hs] |
| AMEX60DD012583 | SPEN[nr] |
| AMEX60DD049140 | SLC25A15.2.L[nr] |
| AMEX60DD048220 | LOC101935754[nr]\|BIVM-ERCC5[hs] |
| AMEX60DDU001000828 | LOC115476883[nr]\|PIEZO2[hs] |
| AMEX60DDU001004509 | WDR92 |
| AMEX60DD026214 | CHPF2 |
| AMEX60DD026810 | AMEX60DD026810 |
| AMEX60DD044611 | AMEX60DD044611 |
| AMEX60DD032349 | AMEX60DD032349 |
| AMEX60DD010798 | PHF1 |
| AMEX60DD027923 | FAM53C |
| AMEX60DD003597 | LOC114595149[nr] |
| AMEX60DDU001039093 | SLC4A1AP |
| AMEX60DDU001022489 | AMEX60DDU001022489 |
| AMEX60DD038740 | TENT4A |
| AMEX60DD011481 | LOC104141540[nr]\|YLPM1[hs] |
| AMEX60DD012996 | LOC115077996[nr]\|ARHGEF15[hs] |
| AMEX60DDU001014449 | AMEX60DDU001014449 |
| AMEX60DDU001003815 | DUS4L[nr]\|DUS4L-BCAP29[hs] |
| AMEX60DD046294 | PRADC1 |
| AMEX60DDU001035205 | WDR3[nr] |

| | |
|---|---|
| AMEX60DDU001038981 | AMEX60DDU001038981 |
| AMEX60DD008591 | LOC102258974[nr]\|PPIL1[hs] |
| AMEX60DD010646 | LOC115468282[nr]\|TRIM39[hs] |
| AMEX60DDU001017544 | LOC115084588[nr] |
| AMEX60DD032976 | AMEX60DD032976 |
| AMEX60DDU001017875 | AMEX60DDU001017875 |
| AMEX60DDU001032874 | AMEX60DDU001032874 |
| AMEX60DD002798 | DMTN |
| AMEX60DD040316 | ENY2 |
| AMEX60DD010543 | LOC112547415[nr] |
| AMEX60DD022554 | CCNB3 |
| AMEX60DD049241 | LOC104465167[nr]\|FRY[hs] |
| AMEX60DDU001006085 | AMEX60DDU001006085 |
| AMEX60DD024187 | AMEX60DD024187 |
| AMEX60DD001405 | LOC115469338[nr]\|GKN1[hs] |
| AMEX60DD010769 | SMAX5B_007995[nr]\|TUBB[hs] |
| AMEX60DD041283 | LOC102500965[nr]\|ZNF132[hs] |
| AMEX60DD025109 | KLC2 |
| AMEX60DD052705 | LOC103768157[nr]\|JAKMIP3[hs] |
| AMEX60DDU001021281 | LOC115476309[nr] |
| AMEX60DD029259 | AMEX60DD029259 |
| AMEX60DDU001024409 | AMEX60DDU001024409 |
| AMEX60DD028921 | TCF7 |
| AMEX60DDU001036941 | AMEX60DDU001036941 |
| AMEX60DDU001010124 | AMEX60DDU001010124 |
| AMEX60DDU001026743 | AMEX60DDU001026743 |
| AMEX60DDU001003064 | CHIC1 |
| AMEX60DDU001021666 | AMEX60DDU001021666 |
| AMEX60DD051796 | LOC115470366[nr]\|KIFBP[hs] |
| AMEX60DDU001029739 | AMEX60DDU001029739 |
| AMEX60DDU001005716 | AMEX60DDU001005716 |
| AMEX60DD009839 | AMEX60DD009839 |
| AMEX60DD052044 | PHC2 |
| AMEX60DD046492 | LOC107375874[nr]\|ZFP2[hs] |
| AMEX60DD012002 | AMEX60DD012002 |
| AMEX60DD037500 | LOC104150575[nr]\|HS6ST2[hs] |
| AMEX60DD017570 | LOC115080644[nr]\|ZNF184[hs] |
| AMEX60DD001432 | AMEX60DD001432 |
| AMEX60DDU001034873 | AMEX60DDU001034873 |
| AMEX60DD006444 | PARVB |
| AMEX60DD020940 | HS3ST2 |
| AMEX60DD054195 | AMEX60DD054195 |
| AMEX60DD039374 | AMEX60DD039374 |
| AMEX60DD048868 | PCDH9[hs] |
| AMEX60DD001092 | WSB2[nr] |

| | |
|---|---|
| AMEX60DDU001020982 | AMEX60DDU001020982 |
| AMEX60DD003146 | TFRC[nr]\|TFR2[hs] |
| AMEX60DDU001032921 | AMEX60DDU001032921 |
| AMEX60DD018757 | RWDD3 |
| AMEX60DD056500 | LOC100618798[nr] |
| AMEX60DD043244 | RMI1 |
| AMEX60DD042477 | MSH3 |
| AMEX60DDU001004449 | AMEX60DDU001004449 |
| AMEX60DD034586 | LOC115094268[nr]\|ZNF10[hs] |
| AMEX60DD010535 | LOC115081436[nr] |
| AMEX60DD017781 | NFATC3 |
| AMEX60DD049447 | AMEX60DD049447 |
| AMEX60DD004681 | LDHA |
| AMEX60DD017493 | LOC112546574[nr]\|PLA2G4C[hs] |
| AMEX60DD043940 | GRHPR.1.L[nr] |
| AMEX60DD002531 | ROHU_007132[nr] |
| AMEX60DD042920 | SLC12A2[hs] |
| AMEX60DD051000 | LOC102353832[nr]\|LMO4[hs] |
| AMEX60DDU001015162 | AMEX60DDU001015162 |
| AMEX60DD051141 | MASP2 |
| AMEX60DDU001004722 | LOC104942223[nr] |
| AMEX60DDU001031143 | AMEX60DDU001031143 |
| AMEX60DD050103 | LOC112543511[nr] |
| AMEX60DDU001023174 | AMEX60DDU001023174 |
| AMEX60DD000587 | MPHOSPH9 |
| AMEX60DDU001030077 | IP6K3[nr] |
| AMEX60DD049479 | AMEX60DD049479 |
| AMEX60DD004976 | AMEX60DD004976 |
| AMEX60DDU001021638 | AMEX60DDU001021638 |
| AMEX60DD050906 | PAXX |
| AMEX60DD013403 | AMEX60DD013403 |
| AMEX60DD032416 | LOC109916227[nr]\|KCTD1[hs] |
| AMEX60DD032408 | AMEX60DD032408 |
| AMEX60DDU001007836 | LOC115464621[nr]\|ZNF850[hs] |
| AMEX60DD020521 | JMJD4 |
| AMEX60DD028743 | CPEB4 |
| AMEX60DD023668 | FBXW12 |
| AMEX60DDU001003284 | AMEX60DDU001003284 |
| AMEX60DDU001037765 | PEX12 |
| AMEX60DDU001031394 | AMEX60DDU001031394 |
| AMEX60DD049548 | CWC15[nr] |
| AMEX60DD047231 | LOC114635722[nr]\|CBR1[hs] |
| AMEX60DD013011 | AMEX60DD013011 |
| AMEX60DD009945 | SAMD14 |
| AMEX60DD053438 | LOC103281476[nr]\|ZNF850[hs] |

| | |
| --- | --- |
| AMEX60DDU001009604 | AMEX60DDU001009604 |
| AMEX60DDU001020597 | EPDR1 |
| AMEX60DDU001009265 | XELAEV_18004848MG[nr] |
| AMEX60DD056784 | LOC115466422[nr] |
| AMEX60DD048284 | AMEX60DD048284 |
| AMEX60DD003639 | MTMR10 |
| AMEX60DD023033 | PRDM9 |
| AMEX60DD010752 | LOC115080798[nr]\|HSPA8[hs] |
| AMEX60DD006222 | GNAI1 |
| AMEX60DD044742 | PRPS2 |
| AMEX60DD009189 | LOC115650876[nr] |
| AMEX60DD012633 | PFN1[nr] |
| AMEX60DD030250 | LOC115476708[nr]\|PCDHGA12[hs] |
| AMEX60DD045151 | GASK1B |
| AMEX60DD041168 | AMEX60DD041168 |
| AMEX60DD019933 | LOC101595094[nr]\|ZFP2[hs] |
| AMEX60DD042659 | AMEX60DD042659 |
| AMEX60DDU001000551 | AMEX60DDU001000551 |
| AMEX60DD009046 | AMEX60DD009046 |
| AMEX60DD047178 | AMEX60DD047178 |
| AMEX60DDU001018461 | LOC113405784[nr]\|DUT[hs] |
| AMEX60DD048638 | AMEX60DD048638 |
| AMEX60DDU001005318 | LOC112546540[nr] |
| AMEX60DD030446 | RPSA.S[nr]\|RPSA[hs] |
| AMEX60DD042324 | LOC108351962[nr] |
| AMEX60DDU001023729 | GSONMT00075035001[nr] |
| AMEX60DD023730 | ERC2 |
| AMEX60DD012086 | DCAF4 |
| AMEX60DD014183 | AMEX60DD014183 |
| AMEX60DD018376 | AMEX60DD018376 |
| AMEX60DD019683 | AMEX60DD019683 |
| AMEX60DD021293 | AMEX60DD021293 |
| AMEX60DD048829 | TBC1D4 |
| AMEX60DD002438 | RPL18A |
| AMEX60DD032342 | GM13212[nr]\|ZNF84[hs] |
| AMEX60DD029476 | COPZ1 |
| AMEX60DD038286 | AMEX60DD038286 |
| AMEX60DD045293 | AMEX60DD045293 |
| AMEX60DDU001018979 | LOC568735[nr] |
| AMEX60DD040408 | EOD39_5425[nr]\|SNTB1[hs] |
| AMEX60DD010274 | AMEX60DD010274 |
| AMEX60DD043606 | LOC115094265[nr] |
| AMEX60DDU001006465 | SMYD3 |
| AMEX60DDU001004439 | AMEX60DDU001004439 |
| AMEX60DD049509 | ASZ78_016443[nr] |

| | |
|---|---|
| AMEX60DD009160 | MED20 |
| AMEX60DD030912 | SLC16A5 |
| AMEX60DD038513 | AB205_0031790[nr]\|FAM8A1[hs] |
| AMEX60DDU001018117 | TRANK1 |
| AMEX60DD024299 | ACP7 |
| AMEX60DD055840 | KCNJ3 |
| AMEX60DD023755 | AMEX60DD023755 |
| AMEX60DD049438 | SLN[nr] |
| AMEX60DD018220 | AMEX60DD018220 |
| AMEX60DD039996 | AMEX60DD039996 |
| AMEX60DD003940 | CSKMT.L[nr] |
| AMEX60DD049568 | HEPHL1 |
| AMEX60DD021850 | RAB18 |
| AMEX60DDU001018037 | AMEX60DDU001018037 |
| AMEX60DD054481 | LRWD1 |
| AMEX60DD018576 | PTGS2 |
| AMEX60DD048189 | LOC102353776[nr]\|TM9SF2[hs] |
| AMEX60DD031084 | LOC102463999[nr]\|SAMD9L[hs] |
| AMEX60DD015549 | EXOSC6.L[nr] |
| AMEX60DD010910 | AMEX60DD010910 |
| AMEX60DD049159 | AMEX60DD049159 |
| AMEX60DD045693 | LOC108698892[nr]\|ERV3-2[hs] |
| AMEX60DD033181 | DDX1 |
| AMEX60DDU001000346 | AMEX60DDU001000346 |
| AMEX60DD032562 | EIF2B4[nr] |
| AMEX60DDU001010719 | LOC115097153[nr]\|POR[hs] |
| AMEX60DDU001012110 | AMEX60DDU001012110 |
| AMEX60DD015077 | AMEX60DD015077 |
| AMEX60DD005520 | N/A |
| AMEX60DDU001003464 | GSONMT00020031001[nr]\|UNKNOWN[hs] |
| AMEX60DD008779 | PPARD |
| AMEX60DD037925 | AMEX60DD037925 |
| AMEX60DDU001008806 | PARPI_0025581[nr] |
| AMEX60DDU001032925 | E1301_TTI003913[nr] |
| AMEX60DD016244 | RCN3[nr]\|CALU[hs] |
| AMEX60DD024170 | LOC115471915[nr]\|HYAL2[hs] |
| AMEX60DD040790 | FAM83H |
| AMEX60DDU001008444 | LOC102461666[nr] |
| AMEX60DD051182 | AMEX60DD051182 |
| AMEX60DDU001035023 | AMEX60DDU001035023 |
| AMEX60DD048215 | LOC104321027[nr]\|HCG29790[hs] |
| AMEX60DD048458 | AMEX60DD048458 |
| AMEX60DD043643 | LOC115094268[nr]\|ZNF33A[hs] |
| AMEX60DD009382 | AMEX60DD009382 |
| AMEX60DD015679 | AMEX60DD015679 |

| | |
|---|---|
| AMEX60DDU001030215 | AMEX60DDU001030215 |
| AMEX60DDU001014651 | LOC115091842[nr]\|NEU3[hs] |
| AMEX60DD021645 | LOC115083222[nr]\|PTPRN2[hs] |
| AMEX60DDU001010779 | EIF3G |
| AMEX60DDU001017207 | AMEX60DDU001017207 |
| AMEX60DD002270 | AMEX60DD002270 |
| AMEX60DD052612 | AMEX60DD052612 |
| AMEX60DD006251 | LOC115098684[nr]\|DCLRE1C[hs] |
| AMEX60DD054983 | FZD7 |
| AMEX60DD025523 | FGD1 |
| AMEX60DDU001027396 | AMEX60DDU001027396 |
| AMEX60DDU001000227 | AMEX60DDU001000227 |
| AMEX60DDU001000824 | AMEX60DDU001000824 |
| AMEX60DDU001030354 | CFAP410 |
| AMEX60DD039745 | PENK |
| AMEX60DD018504 | RGS1 |
| AMEX60DD039740 | CHCHD7 |
| AMEX60DD026844 | LOC113018054[nr] |
| AMEX60DD050905 | CLIC3 |
| AMEX60DD053535 | OPCML[nr]\|NTM[hs] |
| AMEX60DD001398 | AMEX60DD001398 |
| AMEX60DD002713 | POLR2D[nr] |
| AMEX60DDU001003185 | AMEX60DDU001003185 |
| AMEX60DDU001025706 | AMEX60DDU001025706 |
| AMEX60DDU001007697 | AMEX60DDU001007697 |
| AMEX60DDU001029187 | AMEX60DDU001029187 |
| AMEX60DD005332 | KBTBD4 |
| AMEX60DD020267 | D9C73_028124[nr] |
| AMEX60DD038136 | C2H7ORF57[nr]\|C7ORF57[hs] |
| AMEX60DD005728 | LOC108708109[nr]\|UMOD[hs] |
| AMEX60DD020425 | NUBP2 |
| AMEX60DDU001006710 | AMEX60DDU001006710 |
| AMEX60DD025996 | MAP2K3 |
| AMEX60DD024432 | AMEX60DD024432 |
| AMEX60DDU001014417 | LOC115083494[nr] |
| AMEX60DDU001031629 | AMEX60DDU001031629 |
| AMEX60DDU001038554 | N/A |
| AMEX60DDU001026390 | AMEX60DDU001026390 |
| AMEX60DD014822 | DAP3 |
| AMEX60DDU001004130 | AMEX60DDU001004130 |
| AMEX60DD054142 | AMEX60DD054142 |
| AMEX60DD024208 | RBM6 |
| AMEX60DD044193 | CUNH4ORF17[nr] |
| AMEX60DD004762 | AKIP1 |
| AMEX60DD025624 | AMEX60DD025624 |

| | |
| --- | --- |
| AMEX60DD041807 | FECH |
| AMEX60DD024839 | MYPOP |
| AMEX60DD042176 | LOC115462267[nr]\|ATPSCKMT[hs] |
| AMEX60DDU001014986 | AMEX60DDU001014986 |
| AMEX60DDU001024960 | AMEX60DDU001024960 |
| AMEX60DD033725 | PGM3 |
| AMEX60DD053735 | LOC100567753[nr] |
| AMEX60DD017186 | AMEX60DD017186 |
| AMEX60DD022512 | AMEX60DD022512 |
| AMEX60DD003962 | EOD39_17179[nr] |
| AMEX60DD033969 | SRSF12 |
| AMEX60DDU001039535 | AMEX60DDU001039535 |
| AMEX60DD001456 | AMEX60DD001456 |
| AMEX60DDU001008732 | AMEX60DDU001008732 |
| AMEX60DD036875 | LOC115464621[nr]\|ZNF850[hs] |
| AMEX60DDU001005022 | GGA3 |
| AMEX60DDU001031924 | AMEX60DDU001031924 |
| AMEX60DD000945 | RNF215 |
| AMEX60DD036669 | LOC114199491[nr]\|ZNF268[hs] |
| AMEX60DD049492 | MMP3/10B[nr]\|MMP3[hs] |
| AMEX60DDU001010592 | UY3_10192[nr] |
| AMEX60DDU001040904 | AMEX60DDU001040904 |
| AMEX60DDU001041340 | AMEX60DDU001041340 |
| AMEX60DD043210 | PCSK5 |
| AMEX60DD051043 | ANAPC2 |
| AMEX60DDU001008378 | AMEX60DDU001008378 |
| AMEX60DD000482 | LIMK2 |
| AMEX60DD021085 | SUV39H1 |
| AMEX60DD039411 | LOC104841575[nr]\|SEH1L[hs] |
| AMEX60DDU001010280 | HS2ST1 |
| AMEX60DDU001000947 | AMEX60DDU001000947 |
| AMEX60DDU001023421 | AMEX60DDU001023421 |
| AMEX60DD014285 | EBI3 |
| AMEX60DD055532 | MCM3AP |
| AMEX60DD006348 | YAF2 |
| AMEX60DD043418 | TOPORS |
| AMEX60DD045814 | LOC109072201[nr]\|QDPR[hs] |
| AMEX60DD054312 | TIMM22 |
| AMEX60DDU001017499 | D4764_09G0005600[nr] |
| AMEX60DD013634 | PTBP1 |
| AMEX60DDU001032361 | AMEX60DDU001032361 |
| AMEX60DDU001016671 | AMEX60DDU001016671 |
| AMEX60DD047463 | AMEX60DD047463 |
| AMEX60DD025830 | RRN3 |
| AMEX60DDU001031915 | AMEX60DDU001031915 |

| | |
| --- | --- |
| AMEX60DDU001021028 | AMEX60DDU001021028 |
| AMEX60DD013992 | ASZ78_001754[nr]\|SUGP2[hs] |
| AMEX60DDU001030219 | LOC106705746[nr]\|LOC105373926[hs] |
| AMEX60DD015519 | SLC38A7 |
| AMEX60DD005800 | AMEX60DD005800 |
| AMEX60DD053364 | CHST15 |
| AMEX60DD011054 | KLC1 |
| AMEX60DD031555 | AMEX60DD031555 |
| AMEX60DDU001024158 | AMEX60DDU001024158 |
| AMEX60DD021410 | ZBTB47 |
| AMEX60DD016921 | LOC115078110[nr]\|ATP1A2[hs] |
| AMEX60DDU001004715 | LOC102461666[nr] |
| AMEX60DD040478 | WASHC5 |
| AMEX60DD025234 | TMED10L[nr]\|TMED10[hs] |
| AMEX60DD040934 | LOC115594719[nr] |
| AMEX60DDU001020586 | ROHU_029630[nr] |
| AMEX60DD044510 | LOC107983103[nr] |
| AMEX60DD000804 | GLTP |
| AMEX60DD006408 | AMEX60DD006408 |
| AMEX60DD033724 | DOP1A |
| AMEX60DD029937 | RAB5B |
| AMEX60DD038733 | AMEX60DD038733 |
| AMEX60DDU001019087 | AMEX60DDU001019087 |
| AMEX60DDU001009058 | ISLET2[nr]\|ISL1[hs] |
| AMEX60DDU001029243 | AMEX60DDU001029243 |
| AMEX60DD028478 | POL[nr]\|PEG10[hs] |
| AMEX60DD005276 | H355_007947[nr]\|AMBRA1[hs] |
| AMEX60DD040588 | KCNK9 |
| AMEX60DDU001022009 | AMEX60DDU001022009 |
| AMEX60DD025308 | NAA40 |
| AMEX60DD014889 | ZBTB7B |
| AMEX60DDU001012197 | AMEX60DDU001012197 |
| AMEX60DD052744 | INSYN2A |
| AMEX60DD055309 | SPATS2L |
| AMEX60DDU001001407 | AMEX60DDU001001407 |
| AMEX60DD014348 | AMEX60DD014348 |
| AMEX60DD054215 | AUTS2 |
| AMEX60DD008024 | SMKR1[hs] |
| AMEX60DD006116 | AK2 |
| AMEX60DDU001018737 | LOC107106186[nr]\|ZNF268[hs] |
| AMEX60DDU001041472 | AMEX60DDU001041472 |
| AMEX60DD009505 | LOC114581947[nr] |
| AMEX60DD016197 | LRRC4B |
| AMEX60DDU001036545 | AMEX60DDU001036545 |
| AMEX60DD007922 | ODF3.L[nr]\|ODF3[hs] |

| | |
|---|---|
| AMEX60DD011914 | NDUFAF1 |
| AMEX60DDU001030542 | LOC113746826[nr] |
| AMEX60DD011922 | ZNF106 |
| AMEX60DD054417 | RHBDD2 |
| AMEX60DDU001010037 | AMEX60DDU001010037 |
| AMEX60DD003446 | SPG21 |
| AMEX60DD001153 | AMEX60DD001153 |
| AMEX60DD023596 | TRNT1 |
| AMEX60DD051610 | PPIH |
| AMEX60DD020360 | ABCA3 |
| AMEX60DD012110 | CCDC177 |
| AMEX60DD035636 | UGP2 |
| AMEX60DD048988 | RNASEH2B |
| AMEX60DDU001033698 | FBXO2[hs] |
| AMEX60DD013012 | WRAP53 |
| AMEX60DD011365 | LOC115080906[nr] |
| AMEX60DD016853 | PPOX |
| AMEX60DD017423 | LOC102387306[nr] |
| AMEX60DD033713 | UBE3D |
| AMEX60DD049877 | LOC115468330[nr]\|TRPC3[hs] |
| AMEX60DD025661 | TFE3 |
| AMEX60DDU001035098 | NAP1L1.S[nr] |
| AMEX60DD035059 | ATL2 |
| AMEX60DD001509 | EEF1AKMT4 |
| AMEX60DD026949 | LOC115088534[nr]\|HARBI1[hs] |
| AMEX60DD007958 | AMEX60DD007958 |
| AMEX60DD050074 | ARFIP2 |
| AMEX60DD048162 | FGF14 |
| AMEX60DD003351 | LOC115459848[nr]\|MFAP1[hs] |
| AMEX60DD023460 | CHCHD4 |
| AMEX60DDU001008674 | AMEX60DDU001008674 |
| AMEX60DD056445 | LOC102737873[nr]\|ZNF814[hs] |
| AMEX60DDU001019294 | AMEX60DDU001019294 |
| AMEX60DD030902 | MRPS7.L[nr]\|MRPS7[hs] |
| AMEX60DD009017 | SLC41A1 |
| AMEX60DD007968 | IRF5 |
| AMEX60DDU001029583 | PTTG1 |
| AMEX60DDU001038608 | LOC102461666[nr] |
| AMEX60DD018217 | DARS2[nr] |
| AMEX60DD015883 | AMEX60DD015883 |
| AMEX60DD005053 | FADD |
| AMEX60DD032786 | EXTL3 |
| AMEX60DDU001019658 | TRANK1 |
| AMEX60DD029356 | GGA1[nr] |
| AMEX60DDU001012364 | LOC108713520[nr] |

| | |
| --- | --- |
| AMEX60DDU001039088 | AMEX60DDU001039088 |
| AMEX60DD046512 | LOC115087901[nr]\|PDCD4[hs] |
| AMEX60DDU001016263 | AMEX60DDU001016263 |
| AMEX60DDU001022585 | AMEX60DDU001022585 |
| AMEX60DDU001035534 | AMEX60DDU001035534 |
| AMEX60DD038143 | TNS3 |
| AMEX60DD052297 | ECHS1 |
| AMEX60DDU001025755 | AMEX60DDU001025755 |
| AMEX60DD011174 | ANGEL1 |
| AMEX60DD038508 | KIF13A |
| AMEX60DDU001010488 | LOC104942223[nr] |
| AMEX60DD051191 | AMEX60DD051191 |
| AMEX60DD024338 | MED29.L[nr]\|MED29[hs] |
| AMEX60DD009979 | LOC115481662[nr]\|KCNJ3[hs] |
| AMEX60DD054714 | LOC115456688[nr]\|SLC47A1[hs] |
| AMEX60DD017983 | LOC103106808[nr] |
| AMEX60DD027012 | PCMTD1[nr]\|PCMTD2[hs] |
| AMEX60DDU001038280 | LOC106702273[nr]\|ENV[hs] |
| AMEX60DD031145 | CACNG5 |
| AMEX60DD038629 | ZCCHC2 |
| AMEX60DD000662 | ARPC3 |
| AMEX60DD010201 | CDK5RAP3 |
| AMEX60DD050399 | PRRC2B[nr] |
| AMEX60DDU001023451 | LOC106098505[nr] |
| AMEX60DD039430 | UAFA[nr] |
| AMEX60DD037916 | CRTAP |
| AMEX60DD026526 | LOC114763647[nr]\|ZKSCAN7[hs] |
| AMEX60DD004511 | MGC82347[nr]\|CTSD[hs] |
| AMEX60DDU001036564 | AMEX60DDU001036564 |
| AMEX60DD042069 | ITGA1 |
| AMEX60DD031214 | MAP2K6 |
| AMEX60DDU001027338 | AMEX60DDU001027338 |
| AMEX60DD010961 | AMEX60DD010961 |
| AMEX60DD044196 | LOC115461129[nr]\|ADH7[hs] |
| AMEX60DD015742 | AMEX60DD015742 |
| AMEX60DD020504 | WNT9A |
| AMEX60DD027633 | LOC115475866[nr]\|ADA[hs] |
| AMEX60DD007873 | GOLGB1 |
| AMEX60DD055179 | LOC115093769[nr]\|ASNSD1[hs] |
| AMEX60DDU001004054 | AMEX60DDU001004054 |
| AMEX60DD008780 | LOC115482113[nr]\|HCG17664[hs] |
| AMEX60DDU001032933 | AMEX60DDU001032933 |
| AMEX60DD029014 | KLHL3 |
| AMEX60DDU001017031 | AMEX60DDU001017031 |
| AMEX60DD039715 | MRPL15 |

| | |
|---|---|
| AMEX60DD030900 | MIF4GD[nr]\|SLC25A19[hs] |
| AMEX60DD024908 | AMEX60DD024908 |
| AMEX60DDU001008179 | LOC112543511[nr] |
| AMEX60DD041459 | LOC115077699[nr]\|CASR[hs] |
| AMEX60DD026091 | LOC102942883[nr]\|ZNF184[hs] |
| AMEX60DD013728 | ROHU_035668[nr] |
| AMEX60DD024257 | AMEX60DD024257 |
| AMEX60DD017658 | LSM14[nr]\|LSM14A[hs] |
| AMEX60DD016041 | LUC7L3 |
| AMEX60DD028293 | PYCARD |
| AMEX60DDU001004214 | DKFZP434K171 |
| AMEX60DD048989 | DLEU7 |
| AMEX60DDU001013901 | RFTN1 |
| AMEX60DD040381 | AMEX60DD040381 |
| AMEX60DD005577 | LOC108701822[nr] |
| AMEX60DD035054 | LOC106901575[nr]\|SRSF7[hs] |
| AMEX60DD053848 | AMEX60DD053848 |
| AMEX60DDU001040177 | AMEX60DDU001040177 |
| AMEX60DD033869 | AMEX60DD033869 |
| AMEX60DDU001010226 | RASAL1[nr] |
| AMEX60DDU001014701 | AMEX60DDU001014701 |
| AMEX60DD042919 | SLC12A2.L[nr]\|SLC12A2[hs] |
| AMEX60DD025420 | AHNAK2L[nr]\|EEF1G[hs] |
| AMEX60DD008544 | AMEX60DD008544 |
| AMEX60DDU001020635 | AMEX60DDU001020635 |
| AMEX60DDU001004743 | LOC115080906[nr] |
| AMEX60DDU001026163 | AMEX60DDU001026163 |
| AMEX60DD029392 | LOC115094715[nr]\|ZNF813[hs] |
| AMEX60DD011943 | JMJD7 |
| AMEX60DD023493 | AMEX60DD023493 |
| AMEX60DDU001004472 | AMEX60DDU001004472 |
| AMEX60DD056810 | LOC115464552[nr]\|ZNF567[hs] |
| AMEX60DD003910 | HMG20A |
| AMEX60DD030166 | TBC1D9B |
| AMEX60DD009019 | RAB29 |
| AMEX60DDU001037591 | AMEX60DDU001037591 |
| AMEX60DD046584 | LOC112983303[nr]\|GLIPR1[hs] |
| AMEX60DD038080 | EPDR1[nr] |
| AMEX60DD029834 | BCDIN3D |
| AMEX60DD034210 | LOC115090287[nr] |
| AMEX60DD017045 | TUBB3.L[nr]\|TUBB3[hs] |
| AMEX60DDU001020120 | AMEX60DDU001020120 |
| AMEX60DDU001028297 | AMEX60DDU001028297 |
| AMEX60DD031548 | AMEX60DD031548 |
| AMEX60DDU001025539 | AMEX60DDU001025539 |

| | |
|---|---|
| AMEX60DD001838 | PTX3 |
| AMEX60DD049699 | AMEX60DD049699 |
| AMEX60DD056562 | LOC106566138[nr]\|ZNF570[hs] |
| AMEX60DD055269 | SF3B1 |
| AMEX60DD036043 | TRAF5 |
| AMEX60DD008939 | AMEX60DD008939 |
| AMEX60DD019374 | AMEX60DD019374 |
| AMEX60DD047129 | ZBTB21 |
| AMEX60DDU001032306 | AMEX60DDU001032306 |
| AMEX60DD041032 | LOC115460399[nr]\|SPATC1L[hs] |
| AMEX60DD020523 | ZBED9[hs] |
| AMEX60DD032042 | ILF3 |
| AMEX60DD048170 | NALCN |
| AMEX60DD055675 | ITGA6 |
| AMEX60DD055427 | LOC115081982[nr] |
| AMEX60DD035524 | REPS1 |
| AMEX60DD029586 | AMEX60DD029586 |
| AMEX60DDU001009808 | LOC108698892[nr]\|NYNRIN[hs] |
| AMEX60DD035687 | AMEX60DD035687 |
| AMEX60DDU001007088 | LOC102461666[nr] |
| AMEX60DDU001018367 | AMEX60DDU001018367 |
| AMEX60DD032108 | SMAX5B_007995[nr]\|TUBB4B[hs] |
| AMEX60DDU001025603 | XELAEV_18042632MG[nr] |
| AMEX60DD035173 | TAGAP |
| AMEX60DDU001029347 | LOC103278924[nr] |
| AMEX60DD051544 | MICOS10 |
| AMEX60DD030610 | LOC115090774[nr]\|FN3K[hs] |
| AMEX60DD001665 | RFC4 |
| AMEX60DD021811 | ZNF438 |
| AMEX60DD030289 | PTTG1 |
| AMEX60DDU001003795 | DUS4L |
| AMEX60DD003522 | LINS1 |
| AMEX60DD008753 | PACSIN1 |
| AMEX60DDU001027258 | D9C73_028124[nr] |
| AMEX60DDU001008456 | AMEX60DDU001008456 |
| AMEX60DD053724 | AMEX60DD053724 |
| AMEX60DD018459 | PRKAB2 |
| AMEX60DDU001020497 | AMEX60DDU001020497 |
| AMEX60DDU001027124 | WDR3[nr] |
| AMEX60DD031180 | AMEX60DD031180 |
| AMEX60DD036330 | SUPT7L |
| AMEX60DD006841 | ERGIC2 |
| AMEX60DDU001001818 | AMEX60DDU001001818 |
| AMEX60DD030606 | WDR45B |
| AMEX60DD009622 | NOB1 |

| | |
|---|---|
| AMEX60DD014461 | AP3D1 |
| AMEX60DD035380 | LOC115087047[nr] |
| AMEX60DD033024 | ORF2[nr] |
| AMEX60DD035607 | EI555_013784[nr]\|ACTR2[hs] |
| AMEX60DDU001037020 | AMEX60DDU001037020 |
| AMEX60DDU001039121 | AMEX60DDU001039121 |
| AMEX60DD053276 | AMEX60DD053276 |
| AMEX60DD011807 | AMEX60DD011807 |
| AMEX60DD011424 | AMEX60DD011424 |
| AMEX60DDU001038264 | LOC108804230[nr]\|SNX14[hs] |
| AMEX60DD012352 | LOC115823720[nr] |
| AMEX60DD003655 | MNS1.L[nr]\|MNS1[hs] |
| AMEX60DD033043 | ATAD2B |
| AMEX60DD038401 | LOC102942826[nr]\|SERPINB10[hs] |
| AMEX60DDU001009704 | LOC108719068[nr] |
| AMEX60DDU001042130 | LOC115561610[nr] |
| AMEX60DD052697 | AMEX60DD052697 |
| AMEX60DD034782 | LOC115464761[nr] |
| AMEX60DD041266 | AMEX60DD041266 |
| AMEX60DD027398 | ZFP64 |
| AMEX60DDU001032308 | AMEX60DDU001032308 |
| AMEX60DDU001036465 | AMEX60DDU001036465 |
| AMEX60DD010650 | LOC106592826[nr]\|LOC105374299[hs] |
| AMEX60DD054387 | LOC101943064[nr]\|SLFN13[hs] |
| AMEX60DDU001000113 | UY3_00081[nr] |
| AMEX60DD017289 | GMDS |
| AMEX60DD048062 | LOC106930827[nr] |
| AMEX60DD015645 | AMEX60DD015645 |
| AMEX60DD014298 | AMEX60DD014298 |
| AMEX60DDU001040894 | AMEX60DDU001040894 |
| AMEX60DD027046 | TCEA2 |
| AMEX60DD004997 | NELL1 |
| AMEX60DDU001026048 | LOC112543511[nr] |
| AMEX60DDU001023626 | ROHU_036853[nr] |
| AMEX60DDU001011188 | AMEX60DDU001011188 |
| AMEX60DD007096 | LOC115075212[nr]\|CTSV[hs] |
| AMEX60DD023324 | AMEX60DD023324 |
| AMEX60DDU001023012 | XELAEV_18045817MG[nr] |
| AMEX60DDU001030692 | AMEX60DDU001030692 |
| AMEX60DD005851 | AMEX60DD005851 |
| AMEX60DDU001030016 | AMEX60DDU001030016 |
| AMEX60DD000577 | AMEX60DD000577 |
| AMEX60DD018540 | B3GALT2 |
| AMEX60DD049461 | AASDHPPT |
| AMEX60DD021112 | LOC102697506[nr]\|MYH8[hs] |

| | |
|---|---|
| AMEX60DD011939 | ACOT4[nr]\|ACOT2[hs] |
| AMEX60DDU001040224 | AMEX60DDU001040224 |
| AMEX60DDU001015204 | IP6K3[nr] |
| AMEX60DD015765 | ZNRD1 |
| AMEX60DD047081 | LOC115076558[nr]\|CD200[hs] |
| AMEX60DD055376 | RPE |
| AMEX60DDU001038249 | AMEX60DDU001038249 |
| AMEX60DDU001019370 | LOC106702273[nr]\|ENV[hs] |
| AMEX60DD052450 | LOC101877801[nr]\|ANTXR1[hs] |
| AMEX60DD049231 | AMEX60DD049231 |
| AMEX60DD000579 | KMT5A |
| AMEX60DD002032 | AB205_0013370[nr]\|GK5[hs] |
| AMEX60DD000941 | MTFP1 |
| AMEX60DDU001024806 | AMEX60DDU001024806 |
| AMEX60DDU001031219 | AMEX60DDU001031219 |
| AMEX60DDU001006613 | AMEX60DDU001006613 |
| AMEX60DD051221 | LOC104157593[nr]\|PTPN11[hs] |
| AMEX60DD050694 | AGPAT2 |
| AMEX60DDU001040590 | BBIP1[nr] |
| AMEX60DD028631 | EMILIN3 |
| AMEX60DD028962 | LOC103529960[nr]\|MACROH2A1[hs] |
| AMEX60DD004095 | LIPC |
| AMEX60DDU001020834 | AMEX60DDU001020834 |
| AMEX60DD013647 | AMEX60DD013647 |
| AMEX60DDU001031525 | AMEX60DDU001031525 |
| AMEX60DD043140 | PIP5K1B |
| AMEX60DD042761 | DCP2 |
| AMEX60DD032294 | AMEX60DD032294 |
| AMEX60DD023132 | GLT8D1 |
| AMEX60DD018689 | LOC115099984[nr]\|NOS1AP[hs] |
| AMEX60DDU001020245 | AMEX60DDU001020245 |
| AMEX60DD026947 | AMEX60DD026947 |
| AMEX60DDU001041908 | AMEX60DDU001041908 |
| AMEX60DDU001040887 | AMEX60DDU001040887 |
| AMEX60DD034681 | AMEX60DD034681 |
| AMEX60DD052235 | ANXA11 |
| AMEX60DD030536 | LOC108702856[nr]\|GSG1L[hs] |
| AMEX60DD012599 | SPEN[nr] |
| AMEX60DD055329 | LOC115474289[nr] |
| AMEX60DD051320 | D4764_10G0011890[nr] |
| AMEX60DDU001014891 | AMEX60DDU001014891 |
| AMEX60DDU001025743 | AMEX60DDU001025743 |
| AMEX60DD050619 | PHF19 |
| AMEX60DD032251 | LOC101938361[nr]\|ZNF544[hs] |
| AMEX60DD011363 | MOK |

| | |
|---|---|
| AMEX60DDU001039482 | AMEX60DDU001039482 |
| AMEX60DDU001026478 | LOC105373926[hs] |
| AMEX60DDU001028965 | AMEX60DDU001028965 |
| AMEX60DD008858 | LOC115074329[nr]\|DCLRE1B[hs] |
| AMEX60DDU001003309 | AMEX60DDU001003309 |
| AMEX60DD042224 | HTR1A |
| AMEX60DD020526 | ALS2CL |
| AMEX60DD025048 | RELA |
| AMEX60DDU001032177 | Y1Q_0014614[nr] |
| AMEX60DD046605 | LOC103347605[nr]\|ZNF84[hs] |
| AMEX60DD045739 | RBPJ[hs] |
| AMEX60DD034924 | AMEX60DD034924 |
| AMEX60DDU001027993 | LOC111189207[nr] |
| AMEX60DDU001024796 | LOC115080906[nr] |
| AMEX60DD043709 | STBD1 |
| AMEX60DDU001038968 | LOC106702273[nr]\|LOC105377641[hs] |
| AMEX60DD028072 | NIF3L1 |
| AMEX60DDU001017854 | LOC111188456[nr] |
| AMEX60DDU001016612 | AMEX60DDU001016612 |
| AMEX60DD003954 | COMMD4 |
| AMEX60DD007403 | AMEX60DD007403 |
| AMEX60DD025831 | RRN3[nr] |
| AMEX60DD025399 | AMEX60DD025399 |
| AMEX60DD051265 | AURKAIP1 |
| AMEX60DDU001017909 | GSONMT00027580001[nr]\|LINC00504[hs] |
| AMEX60DD025980 | AMEX60DD025980 |
| AMEX60DD021176 | IQCE |
| AMEX60DD006550 | LOC115090536[nr] |
| AMEX60DD017492 | AMEX60DD017492 |
| AMEX60DD054074 | LOC112209515[nr] |
| AMEX60DDU001011883 | AMEX60DDU001011883 |
| AMEX60DD047350 | TIAM1 |
| AMEX60DDU001017806 | AMEX60DDU001017806 |
| AMEX60DD054017 | LOC115466397[nr]\|ZNF189[hs] |
| AMEX60DD001306 | AMEX60DD001306 |
| AMEX60DD014556 | CAPS.L[nr]\|CAPSL[hs] |
| AMEX60DD024433 | FAM98C[nr]\|FAM98A[hs] |
| AMEX60DD037699 | AMEX60DD037699 |
| AMEX60DD002020 | ZBTB38 |
| AMEX60DD006534 | POLR3B |
| AMEX60DD000057 | AMEX60DD000057 |
| AMEX60DDU001034542 | AMEX60DDU001034542 |
| AMEX60DD037073 | ZDHHC15 |
| AMEX60DD009171 | LOC115073695[nr]\|PGC[hs] |
| AMEX60DD014443 | BTBD2 |

| | |
|---|---|
| AMEX60DDU001008545 | PYROXD1 |
| AMEX60DDU001037523 | AMEX60DDU001037523 |
| AMEX60DDU001032998 | SVIP |
| AMEX60DD013907 | ANO8 |
| AMEX60DD031035 | DGKE |
| AMEX60DDU001023948 | AMEX60DDU001023948 |
| AMEX60DDU001004088 | LOC115396492[nr] |
| AMEX60DD008479 | AMEX60DD008479 |
| AMEX60DDU001004231 | AMEX60DDU001004231 |
| AMEX60DD007594 | CSRP2 |
| AMEX60DD042409 | LOC112842401[nr]\|ENV[hs] |
| AMEX60DD015902 | RPL29 |
| AMEX60DD010536 | AMEX60DD010536 |
| AMEX60DD004230 | LOC106587733[nr]\|ANP32A[hs] |
| AMEX60DDU001009981 | LOC114595149[nr] |
| AMEX60DD034948 | LATS1 |
| AMEX60DD049477 | AMEX60DD049477 |
| AMEX60DD013440 | XELAEV_18045817MG[nr] |
| AMEX60DD014670 | LOC115480023[nr]\|TIMM44[hs] |
| AMEX60DD029294 | AMEX60DD029294 |
| AMEX60DD018204 | RABGAP1L |
| AMEX60DD037602 | AMEX60DD037602 |
| AMEX60DDU001022420 | AMEX60DDU001022420 |
| AMEX60DD000038 | TMEM132C |
| AMEX60DD008555 | LOC115073688[nr]\|MYBPH[hs] |
| AMEX60DD006021 | NFYC |
| AMEX60DD022580 | LOC115084432[nr]\|TTC30B[hs] |
| AMEX60DD005307 | LOC568735[nr] |
| AMEX60DD027932 | LOC113746826[nr] |
| AMEX60DDU001005951 | AMEX60DDU001005951 |
| AMEX60DD052150 | LOC115482431[nr]\|CELA3B[hs] |
| AMEX60DD055874 | LOC108698892[nr]\|ERV3-2[hs] |
| AMEX60DDU001010748 | AMEX60DDU001010748 |
| AMEX60DDU001019966 | AMEX60DDU001019966 |
| AMEX60DD048270 | TFDP1 |
| AMEX60DDU001009548 | AMEX60DDU001009548 |
| AMEX60DD035634 | VPS54 |
| AMEX60DDU001006322 | AMEX60DDU001006322 |
| AMEX60DDU001024426 | ACSBG1[nr]\|ACSBG2[hs] |
| AMEX60DD003304 | LOC102942883[nr]\|ZNF567[hs] |
| AMEX60DDU001001439 | LOC109072201[nr] |
| AMEX60DDU001002178 | AMEX60DDU001002178 |
| AMEX60DDU001041708 | E1301_TTI005140[nr] |
| AMEX60DDU001038354 | AMEX60DDU001038354 |
| AMEX60DDU001007711 | AMEX60DDU001007711 |

| | |
| --- | --- |
| AMEX60DD029080 | RRP7A |
| AMEX60DD046381 | LOC103174270[nr]\|TRIM39[hs] |
| AMEX60DD012537 | LOC114581928[nr]\|OR2C1[hs] |
| AMEX60DD040866 | PRDM9 |
| AMEX60DD016388 | PIH1D1 |
| AMEX60DDU001016872 | LOC115164323[nr] |
| AMEX60DDU001041106 | AMEX60DDU001041106 |
| AMEX60DD006942 | MICAL3[nr]\|KIAA0819[hs] |
| AMEX60DD007623 | PPP1R12A |
| AMEX60DDU001030510 | LOC108717559[nr] |
| AMEX60DDU001001960 | AMEX60DDU001001960 |
| AMEX60DD027460 | DR999_PMT09435[nr]\|SPATA2[hs] |
| AMEX60DD008400 | AMEX60DD008400 |
| AMEX60DD041866 | AMACR |
| AMEX60DD011191 | DR999_PMT04084[nr] |
| AMEX60DD014730 | AMEX60DD014730 |
| AMEX60DDU001003903 | AMEX60DDU001003903 |
| AMEX60DD014711 | LPL |
| AMEX60DD022948 | Y1Q_0007394[nr] |
| AMEX60DD016615 | ITFG1 |
| AMEX60DDU001015737 | AMEX60DDU001015737 |
| AMEX60DD009351 | AMEX60DD009351 |
| AMEX60DD049094 | AMEX60DD049094 |
| AMEX60DDU001033241 | ATP5PF |
| AMEX60DD031357 | RNF213 |
| AMEX60DD010886 | LOC115466180[nr]\|ABCB9[hs] |
| AMEX60DD047556 | NME7.L[nr]\|NME7[hs] |
| AMEX60DD005956 | LOC115480035[nr]\|ZMYM4[hs] |
| AMEX60DD050257 | AMEX60DD050257 |
| AMEX60DD023412 | AMEX60DD023412 |
| AMEX60DDU001037021 | AMEX60DDU001037021 |
| AMEX60DD009104 | EOD39_11526[nr] |
| AMEX60DDU001029883 | LOC101542680[nr]\|ZNF84[hs] |
| AMEX60DDU001003135 | LOC111196626[nr] |
| AMEX60DD044788 | NDST4 |
| AMEX60DD040780 | LOC108704757[nr] |
| AMEX60DD009533 | AMEX60DD009533 |
| AMEX60DDU001007887 | AMEX60DDU001007887 |
| AMEX60DDU001001888 | AMEX60DDU001001888 |
| AMEX60DD025403 | MTA2 |
| AMEX60DDU001040760 | LOC106530712[nr] |
| AMEX60DDU001010888 | AMEX60DDU001010888 |
| AMEX60DDU001028788 | LOC113837993[nr] |
| AMEX60DD014839 | LOC101939855[nr]\|CLK2[hs] |
| AMEX60DD028017 | ELOB[nr] |

| | |
|---|---|
| AMEX60DDU001003005 | LOC115578480[nr] |
| AMEX60DDU001004752 | AMEX60DDU001004752 |
| AMEX60DDU001038505 | AMEX60DDU001038505 |
| AMEX60DD046943 | FSTL1 |
| AMEX60DD014934 | LOC115089699[nr]\|HERC5[hs] |
| AMEX60DDU001004677 | LOC101938736[nr] |
| AMEX60DD000681 | ATXN2 |
| AMEX60DDU001039690 | XELAEV_18005240MG[nr] |
| AMEX60DDU001012093 | LOC115168852[nr] |
| AMEX60DD028101 | LOC115466359[nr] |
| AMEX60DD000700 | NAA25 |
| AMEX60DD013443 | LOC115078628[nr]\|PELP1[hs] |
| AMEX60DD054751 | P2RX5[nr]\|P2RX4[hs] |
| AMEX60DDU001026105 | AMEX60DDU001026105 |
| AMEX60DD030432 | FBXW11 |
| AMEX60DD017837 | AMFR[hs] |
| AMEX60DDU001014627 | AMEX60DDU001014627 |
| AMEX60DDU001018132 | AMEX60DDU001018132 |
| AMEX60DDU001040023 | AMEX60DDU001040023 |
| AMEX60DD031923 | LOC102366519[nr]\|HOOK2[hs] |
| AMEX60DD055729 | SCN2A[hs] |
| AMEX60DD030156 | AMEX60DD030156 |
| AMEX60DDU001011403 | AMEX60DDU001011403 |
| AMEX60DD036253 | COQ8A |
| AMEX60DD035328 | LOC102742763[nr]\|COG2[hs] |
| AMEX60DD046450 | LOC102830467[nr]\|PRDM9[hs] |
| AMEX60DDU001007737 | AMEX60DDU001007737 |
| AMEX60DD049051 | AMEX60DD049051 |
| AMEX60DDU001010647 | AMEX60DDU001010647 |
| AMEX60DDU001017357 | AMEX60DDU001017357 |
| AMEX60DD006071 | LOC115637622[nr]\|MTMR9[hs] |
| AMEX60DD053259 | EIF3A |
| AMEX60DDU001021990 | AMEX60DDU001021990 |
| AMEX60DDU001018975 | LOC115088534[nr]\|HARBI1[hs] |
| AMEX60DD010894 | PSMB8 |
| AMEX60DD015646 | LOC115660157[nr] |
| AMEX60DD029681 | PFKM |
| AMEX60DD013510 | AMEX60DD013510 |
| AMEX60DD043399 | BNC2 |
| AMEX60DD054802 | SSH2 |
| AMEX60DD012200 | NUBPL |
| AMEX60DDU001020995 | AMEX60DDU001020995 |
| AMEX60DD038902 | ZNF622 |
| AMEX60DD054170 | RFC2 |
| AMEX60DD037301 | AMEX60DD037301 |

| | |
| --- | --- |
| AMEX60DD007568 | LLAP_1511[nr]\|ZBED4[hs] |
| AMEX60DDU001035864 | LOC115374014[nr] |
| AMEX60DDU001006926 | AMEX60DDU001006926 |
| AMEX60DDU001042092 | LOC106702742[nr] |
| AMEX60DDU001032161 | AMEX60DDU001032161 |
| AMEX60DD008344 | SLC5A8 |
| AMEX60DD031659 | AKAP8 |
| AMEX60DD044090 | USO1 |
| AMEX60DD016653 | AMEX60DD016653 |
| AMEX60DD041665 | AMEX60DD041665 |
| AMEX60DD019012 | AMEX60DD019012 |
| AMEX60DD019902 | PLK3 |
| AMEX60DDU001001615 | AMEX60DDU001001615 |
| AMEX60DD040686 | LOC115480882[nr]\|PLCG1[hs] |
| AMEX60DD007252 | PRPF19 |
| AMEX60DDU001037322 | AMEX60DDU001037322 |
| AMEX60DD001074 | LOC115478516[nr] |
| AMEX60DDU001006448 | AMEX60DDU001006448 |
| AMEX60DDU001012940 | AMEX60DDU001012940 |
| AMEX60DD049863 | CLPB.L[nr]\|CLPB[hs] |
| AMEX60DD002503 | DUSP26[nr] |
| AMEX60DD037019 | ZC4H2 |
| AMEX60DDU001022769 | N/A |
| AMEX60DD030063 | FAXDC2 |
| AMEX60DD034358 | LOC114595149[nr] |
| AMEX60DD030435 | HSPA9 |
| AMEX60DD020858 | PRKRA[nr] |
| AMEX60DDU001007218 | LOC102461666[nr] |
| AMEX60DDU001011408 | AMEX60DDU001011408 |
| AMEX60DD047088 | BCL9 |
| AMEX60DDU001014971 | AMEX60DDU001014971 |
| AMEX60DDU001009140 | LOC107982908[nr] |
| AMEX60DDU001025499 | AMEX60DDU001025499 |
| AMEX60DD041011 | AMEX60DD041011 |
| AMEX60DD013814 | LOC109320532[nr]\|RGMB[hs] |
| AMEX60DDU001010669 | AMEX60DDU001010669 |
| AMEX60DDU001028869 | AMEX60DDU001028869 |
| AMEX60DD038904 | MARCHF11 |
| AMEX60DDU001031246 | AMEX60DDU001031246 |
| AMEX60DD050124 | ZNF436[nr] |
| AMEX60DD050240 | ST6GALNAC6 |
| AMEX60DD039502 | TMEM241 |
| AMEX60DD002315 | AMEX60DD002315 |
| AMEX60DD042396 | NSA2 |
| AMEX60DD044365 | AMEX60DD044365 |

| | |
|---|---|
| AMEX60DD031005 | AMEX60DD031005 |
| AMEX60DD042590 | MCTP1 |
| AMEX60DD032288 | AMEX60DD032288 |
| AMEX60DD055048 | NDUFS1 |
| AMEX60DD025815 | AMEX60DD025815 |
| AMEX60DD051627 | AMEX60DD051627 |
| AMEX60DD056546 | AMEX60DD056546 |
| AMEX60DDU001026767 | AMEX60DDU001026767 |
| AMEX60DD041504 | RUSC2 |
| AMEX60DD015450 | E2F4 |
| AMEX60DD052945 | CCH79_00001654[nr]\|PGAM2[hs] |
| AMEX60DD012747 | TMEM256[hs] |
| AMEX60DD003413 | PIAS1 |
| AMEX60DD035568 | PLEKHG1 |
| AMEX60DD032297 | PIGQ |
| AMEX60DD012317 | LOC114789697[nr]\|ZNF420[hs] |
| AMEX60DD039634 | CCDC178 |
| AMEX60DDU001020955 | AMEX60DDU001020955 |
| AMEX60DD045474 | TUSC3 |
| AMEX60DD007681 | NTS |
| AMEX60DD022108 | VIM |
| AMEX60DD047538 | SFT2D2 |
| AMEX60DDU001015973 | AMEX60DDU001015973 |
| AMEX60DD042012 | AMEX60DD042012 |
| AMEX60DD007654 | LOC114661487[nr]\|PPFIA2[hs] |
| AMEX60DDU001002595 | AMEX60DDU001002595 |
| AMEX60DDU001041804 | AMEX60DDU001041804 |
| AMEX60DD011901 | LLAP_8853[nr]\|MAP3K9[hs] |
| AMEX60DD005856 | AMEX60DD005856 |
| AMEX60DD041604 | AQP-H3BL[nr]\|AQP3[hs] |
| AMEX60DD019682 | SPATA6 |
| AMEX60DDU001023269 | AMEX60DDU001023269 |
| AMEX60DDU001038620 | AMEX60DDU001038620 |
| AMEX60DD020784 | AMEX60DD020784 |
| AMEX60DD006247 | ELAPOR2 |
| AMEX60DD029319 | TST |
| AMEX60DDU001028507 | ROHU_007132[nr] |
| AMEX60DD041319 | LOC115815316[nr] |
| AMEX60DD042316 | AP3B1 |
| AMEX60DD018524 | UHMK1 |
| AMEX60DDU001041711 | AMEX60DDU001041711 |
| AMEX60DDU001018313 | AMEX60DDU001018313 |
| AMEX60DD001234 | LMAN2L |
| AMEX60DD038015 | RP9 |
| AMEX60DDU001030560 | AMEX60DDU001030560 |

| | |
| --- | --- |
| AMEX60DDU001012354 | AMEX60DDU001012354 |
| AMEX60DD009943 | ASZ78_008251[nr]\|ACTG1[hs] |
| AMEX60DD035509 | SMIM28 |
| AMEX60DD034995 | IPCEF1 |
| AMEX60DDU001003408 | AMEX60DDU001003408 |
| AMEX60DD006730 | CMAS |
| AMEX60DD034788 | AMEX60DD034788 |
| AMEX60DD050293 | AMEX60DD050293 |
| AMEX60DD012557 | SPEN[nr] |
| AMEX60DD039087 | LOC102345931[nr] |
| AMEX60DD005663 | SH3BGRL3 |
| AMEX60DDU001000732 | AMEX60DDU001000732 |
| AMEX60DD049125 | NEK5 |
| AMEX60DD015012 | SNAPIN |
| AMEX60DDU001004126 | AMEX60DDU001004126 |
| AMEX60DD032479 | DUT |
| AMEX60DD019076 | PKN2 |
| AMEX60DD028887 | LOC115484240[nr]\|SLC22A4[hs] |
| AMEX60DD024810 | AMEX60DD024810 |
| AMEX60DD044957 | AMEX60DD044957 |
| AMEX60DD023910 | UBA3 |
| AMEX60DD010163 | SNF8 |
| AMEX60DD051883 | LOC110469891[nr]\|MACROH2A2[hs] |
| AMEX60DDU001037660 | AMEX60DDU001037660 |
| AMEX60DDU001018017 | AMEX60DDU001018017 |
| AMEX60DDU001000613 | SEZ6[nr] |
| AMEX60DDU001022774 | AMEX60DDU001022774 |
| AMEX60DD047063 | ILDR2.S[nr]\|ILDR2[hs] |
| AMEX60DD033898 | AMEX60DD033898 |
| AMEX60DD025985 | AMEX60DD025985 |
| AMEX60DD009740 | LOC107604271[nr] |
| AMEX60DDU001028759 | AMEX60DDU001028759 |
| AMEX60DDU001029792 | AMEX60DDU001029792 |
| AMEX60DDU001042140 | AMEX60DDU001042140 |
| AMEX60DD052216 | POLR3A |
| AMEX60DD000193 | CHFR |
| AMEX60DD009956 | KAT7 |
| AMEX60DD023089 | AMEX60DD023089 |
| AMEX60DD024249 | RNF123 |
| AMEX60DD025812 | SNX29 |
| AMEX60DD012140 | SPRED1 |
| AMEX60DD048872 | LLAP_5377[nr] |
| AMEX60DDU001008490 | AMEX60DDU001008490 |
| AMEX60DDU001032617 | AMEX60DDU001032617 |
| AMEX60DD050187 | ZNF865[nr]\|ZNF836[hs] |

| | |
| --- | --- |
| AMEX60DD046383 | AMEX60DD046383 |
| AMEX60DD021377 | AMEX60DD021377 |
| AMEX60DD029086 | SYNJ1.L[nr] |
| AMEX60DD017503 | SDR42E1 |
| AMEX60DD041901 | AMEX60DD041901 |
| AMEX60DD038408 | LOC102448323[nr]\|NNMT[hs] |
| AMEX60DDU001015124 | GYG2[nr]\|GYG1[hs] |
| AMEX60DD010576 | LOC115082302[nr] |
| AMEX60DD015640 | LOC108800614[nr] |
| AMEX60DDU001010870 | PKM[hs] |
| AMEX60DDU001004587 | AMEX60DDU001004587 |
| AMEX60DD051258 | INTS11 |
| AMEX60DD027379 | PFDN4 |
| AMEX60DD007287 | NDUFS8.L[nr] |
| AMEX60DD036863 | AMEX60DD036863 |
| AMEX60DDU001002784 | UY3_00081[nr] |
| AMEX60DD050897 | PARPI_0029436[nr] |
| AMEX60DD027336 | BMP7 |
| AMEX60DD028097 | LOC115651385[nr]\|ITGAX[hs] |
| AMEX60DD042013 | NNT |
| AMEX60DD016245 | NOSIP.S[nr]\|NOSIP[hs] |
| AMEX60DD050675 | CARD9 |
| AMEX60DD003687 | AMEX60DD003687 |
| AMEX60DD042489 | AMEX60DD042489 |
| AMEX60DD017766 | LPCAT2[hs] |
| AMEX60DDU001012194 | AMEX60DDU001012194 |
| AMEX60DD022296 | TWIST1 |
| AMEX60DD002928 | LOC102929631[nr]\|TACR1[hs] |
| AMEX60DD039626 | GAREM1 |
| AMEX60DDU001005817 | AMEX60DDU001005817 |
| AMEX60DDU001006563 | AMEX60DDU001006563 |
| AMEX60DDU001039304 | DUSP10 |
| AMEX60DDU001016426 | LOC112545447[nr] |
| AMEX60DD036365 | BN2614_LOCUS10[nr]\|DNAH8[hs] |
| AMEX60DDU001014570 | AMEX60DDU001014570 |
| AMEX60DD051668 | ASCC1 |
| AMEX60DDU001024653 | AMEX60DDU001024653 |
| AMEX60DDU001006215 | LOC106731654[nr] |
| AMEX60DDU001021994 | AMEX60DDU001021994 |
| AMEX60DD011155 | JDP2 |
| AMEX60DDU001040325 | AMEX60DDU001040325 |
| AMEX60DD030086 | AMEX60DD030086 |
| AMEX60DDU001037965 | AMEX60DDU001037965 |
| AMEX60DD046622 | AMEX60DD046622 |
| AMEX60DDU001007512 | AMEX60DDU001007512 |

| | |
|---|---|
| AMEX60DD015548 | IMMP2L |
| AMEX60DD023997 | RPLP2[nr] |
| AMEX60DDU001036544 | LOC112842401[nr]\|ENV[hs] |
| AMEX60DDU001013449 | AMEX60DDU001013449 |
| AMEX60DD051722 | LOC104376575[nr]\|ALOX5[hs] |
| AMEX60DD006927 | IL17RA |
| AMEX60DD035929 | RHOQ |
| AMEX60DD028831 | RNF14 |
| AMEX60DD008495 | PNP[nr] |
| AMEX60DD002008 | PID1 |
| AMEX60DDU001024454 | AMEX60DDU001024454 |
| AMEX60DD021405 | CCDC13 |
| AMEX60DDU001017198 | LOC112547415[nr] |
| AMEX60DDU001038823 | UAP1L1 |
| AMEX60DDU001041049 | AMEX60DDU001041049 |
| AMEX60DDU001035608 | AMEX60DDU001035608 |
| AMEX60DD014369 | NFIC |
| AMEX60DDU001012961 | LOC102461666[nr] |
| AMEX60DD040853 | LOC114789635[nr]\|ZNF420[hs] |
| AMEX60DD040033 | ATP6V0D2[nr]\|ATP6V0D1[hs] |
| AMEX60DD051491 | KIF17[nr] |
| AMEX60DDU001036085 | LOC100130764 |
| AMEX60DDU001030731 | AMEX60DDU001030731 |
| AMEX60DD035641 | WDPCP |
| AMEX60DDU001006014 | AMEX60DDU001006014 |
| AMEX60DDU001001659 | D9C73_028124[nr] |
| AMEX60DDU001008487 | AMEX60DDU001008487 |
| AMEX60DD049181 | SUPT20H |
| AMEX60DD021141 | RBM10 |
| AMEX60DD025464 | AMEX60DD025464 |
| AMEX60DD004515 | TNNI2.S[nr]\|TNNI2[hs] |
| AMEX60DDU001031102 | LOC106706345[nr]\|LOC100128314[hs] |
| AMEX60DD054132 | PIGW |
| AMEX60DD036243 | LOC115086742[nr]\|CAPN14[hs] |
| AMEX60DDU001034171 | CABP1 |
| AMEX60DD035609 | AMEX60DD035609 |
| AMEX60DDU001033324 | AMEX60DDU001033324 |
| AMEX60DDU001040028 | PARPI_0030662[nr] |
| AMEX60DD045206 | TMA16 |
| AMEX60DD004334 | AMEX60DD004334 |
| AMEX60DD004430 | TSPAN4 |
| AMEX60DDU001023813 | AMEX60DDU001023813 |
| AMEX60DD003574 | TM6SF1[nr] |
| AMEX60DDU001009202 | AMEX60DDU001009202 |
| AMEX60DD038862 | AMEX60DD038862 |

| | |
| --- | --- |
| AMEX60DD022903 | LOC103281476[nr] |
| AMEX60DD050329 | PTPA |
| AMEX60DD025458 | LOC115463478[nr]\|SEMA3F[hs] |
| AMEX60DD056490 | LOC104520294[nr]\|ZNF397[hs] |
| AMEX60DD045215 | AMEX60DD045215 |
| AMEX60DDU001008002 | PSME4 |
| AMEX60DD029360 | AMEX60DD029360 |
| AMEX60DD026370 | AMEX60DD026370 |
| AMEX60DD006087 | ZBTB8A |
| AMEX60DDU001018619 | DLA_IT04070[nr] |
| AMEX60DD026056 | AMEX60DD026056 |
| AMEX60DD049424 | XELAEV_18017926MG[nr] |
| AMEX60DDU001024422 | AMEX60DDU001024422 |
| AMEX60DD016239 | UTP18 |
| AMEX60DD014059 | N/A |
| AMEX60DDU001039692 | AMEX60DDU001039692 |
| AMEX60DDU001022621 | USP45 |
| AMEX60DD019653 | LLAP_14162[nr]\|CDKN2C[hs] |
| AMEX60DDU001006834 | AMEX60DDU001006834 |
| AMEX60DD002935 | TACR1 |
| AMEX60DDU001004462 | AMEX60DDU001004462 |
| AMEX60DD035519 | CCDC28A |
| AMEX60DD018407 | AMEX60DD018407 |
| AMEX60DD002119 | LOC112543511[nr] |
| AMEX60DD049044 | LRCH1 |
| AMEX60DD045166 | PPID |
| AMEX60DDU001029747 | AMEX60DDU001029747 |
| AMEX60DD018799 | EIF5 |
| AMEX60DD054316 | PSPH |
| AMEX60DDU001027023 | LOC115435814[nr] |
| AMEX60DDU001006147 | AMEX60DDU001006147 |
| AMEX60DD039559 | SS18[nr]\|SYT-SSX2[hs] |
| AMEX60DD038774 | LOC115094349[nr]\|ZNF613[hs] |
| AMEX60DDU001020454 | AMEX60DDU001020454 |
| AMEX60DD042963 | AMEX60DD042963 |
| AMEX60DD023962 | IPPK |
| AMEX60DDU001041486 | AMEX60DDU001041486 |
| AMEX60DD033494 | DST |
| AMEX60DD004578 | SIRT3[nr] |
| AMEX60DDU001027973 | AMEX60DDU001027973 |
| AMEX60DDU001011691 | LOC108799222[nr]\|NYNRIN[hs] |
| AMEX60DDU001008491 | LOC106702273[nr] |
| AMEX60DD002740 | AMEX60DD002740 |
| AMEX60DD008935 | AMEX60DD008935 |
| AMEX60DDU001011585 | AMEX60DDU001011585 |

| | |
|---|---|
| AMEX60DD024501 | LOC110286014[nr]\|CYP2C18[hs] |
| AMEX60DD032062 | STX10 |
| AMEX60DDU001007268 | Y1Q_0010563[nr] |
| AMEX60DD004775 | SCUBE2 |
| AMEX60DDU001000786 | GNAS.S[nr]\|GNAS[hs] |
| AMEX60DDU001008028 | LOC115080765[nr]\|ZSWIM9[hs] |
| AMEX60DD043628 | LOC115482606[nr]\|ZNF615[hs] |
| AMEX60DD038604 | TERT |
| AMEX60DDU001034356 | AMEX60DDU001034356 |
| AMEX60DD051764 | AMEX60DD051764 |
| AMEX60DDU001029175 | AMEX60DDU001029175 |
| AMEX60DDU001019132 | LOC115077580[nr] |
| AMEX60DD009266 | SDR39U1 |
| AMEX60DDU001010512 | AMEX60DDU001010512 |
| AMEX60DDU001000295 | ZCCHC4[nr]\|FLJ23024[hs] |
| AMEX60DDU001006615 | AMEX60DDU001006615 |
| AMEX60DD021222 | LOC115088534[nr] |
| AMEX60DDU001041988 | UY3_10192[nr] |
| AMEX60DDU001011286 | LOC108717559[nr] |
| AMEX60DDU001021772 | LOC114569086[nr] |
| AMEX60DD025322 | GPR137[nr] |
| AMEX60DD055141 | PIKFYVE |
| AMEX60DDU001009508 | NCEH1.L[nr]\|NCEH1[hs] |
| AMEX60DD055142 | PIKFYVE[nr]\|PIP5K3[hs] |
| AMEX60DD040704 | LOC115460477[nr]\|C8ORF82[hs] |
| AMEX60DDU001023963 | AMEX60DDU001023963 |
| AMEX60DD054242 | MLXIPL[nr] |
| AMEX60DD046264 | NAGK |
| AMEX60DD000689 | ALDH2 |
| AMEX60DD008751 | SMIM29 |
| AMEX60DDU001020446 | AMEX60DDU001020446 |
| AMEX60DDU001033363 | LOC106527161[nr] |
| AMEX60DD049203 | LOC102025376[nr]\|C1ORF52[hs] |
| AMEX60DD020196 | AMEX60DD020196 |
| AMEX60DD020128 | LOC114789697[nr]\|ZNF658[hs] |
| AMEX60DDU001032747 | AMEX60DDU001032747 |
| AMEX60DD002919 | LOC103690508[nr] |
| AMEX60DD036558 | LOC113634882[nr] |
| AMEX60DDU001004324 | AMEX60DDU001004324 |
| AMEX60DD024823 | DMPK |
| AMEX60DD008848 | BCAS2 |
| AMEX60DDU001035376 | AMEX60DDU001035376 |
| AMEX60DD055642 | SSB |
| AMEX60DD052152 | CHUK |
| AMEX60DD015436 | SLC7A6OS |

| | |
| --- | --- |
| AMEX60DD012167 | STXBP6 |
| AMEX60DDU001027254 | AMEX60DDU001027254 |
| AMEX60DDU001008894 | AMEX60DDU001008894 |
| AMEX60DD009065 | AMEX60DD009065 |
| AMEX60DD020342 | RAB11FIP3 |
| AMEX60DD044277 | LAMTOR3 |
| AMEX60DD004650 | LOC115468955[nr]\|FUT3[hs] |
| AMEX60DD040240 | KLF10 |
| AMEX60DD050309 | KYAT1 |
| AMEX60DDU001032873 | AMEX60DDU001032873 |
| AMEX60DD002099 | PARL |
| AMEX60DDU001001394 | AMEX60DDU001001394 |
| AMEX60DDU001028093 | AMEX60DDU001028093 |
| AMEX60DD050840 | SLC31A2 |
| AMEX60DD031841 | COL5A1[hs] |
| AMEX60DDU001034614 | AMEX60DDU001034614 |
| AMEX60DD041101 | LOC101937520[nr]\|ZSCAN22[hs] |
| AMEX60DD038152 | IGFBP3 |
| AMEX60DD019249 | TYW3 |
| AMEX60DD007883 | LOC102571274[nr]\|CHKB-CPT1B[hs] |
| AMEX60DDU001027834 | AMEX60DDU001027834 |
| AMEX60DD044691 | CIB84_012915[nr] |
| AMEX60DD006399 | DNAJC2 |
| AMEX60DD042378 | CERT1 |
| AMEX60DD038661 | DPX16_21124[nr] |
| AMEX60DD046482 | LOC108802115[nr] |
| AMEX60DDU001013507 | AMEX60DDU001013507 |
| AMEX60DDU001039832 | AMEX60DDU001039832 |
| AMEX60DD051591 | LOC115456670[nr]\|HES5[hs] |
| AMEX60DD001300 | AMEX60DD001300 |
| AMEX60DD011715 | AMEX60DD011715 |
| AMEX60DD024440 | AMEX60DD024440 |
| AMEX60DDU001030256 | LOC111947505[nr] |
| AMEX60DD047320 | URB1 |
| AMEX60DDU001006304 | D9C73_028124[nr] |
| AMEX60DD008698 | STK38 |
| AMEX60DD000497 | CABP1[nr] |
| AMEX60DDU001041605 | AMEX60DDU001041605 |
| AMEX60DD018097 | AMEX60DD018097 |
| AMEX60DD009611 | LOC115639235[nr]\|ADCYAP1R1[hs] |
| AMEX60DD047052 | LOC112547415[nr] |
| AMEX60DD008736 | LEMD2 |
| AMEX60DD054810 | CORO6 |
| AMEX60DD007858 | AMEX60DD007858 |
| AMEX60DDU001002846 | PPP6R2 |

| | |
|---|---|
| AMEX60DDU001031197 | AMEX60DDU001031197 |
| AMEX60DD041242 | LOC115464741[nr]\|ZNF17[hs] |
| AMEX60DDU001016535 | SPECC1[nr] |
| AMEX60DD027964 | PRR14 |
| AMEX60DD008972 | AMEX60DD008972 |
| AMEX60DD008398 | LOC109142948[nr]\|RRBP1[hs] |
| AMEX60DD049419 | LOC104043334[nr]\|ATM[hs] |
| AMEX60DD020569 | LOC115084013[nr] |
| AMEX60DDU001007678 | AMEX60DDU001007678 |
| AMEX60DDU001010182 | LOC114595149[nr] |
| AMEX60DD056564 | LOC114763647[nr]\|ZNF585A[hs] |
| AMEX60DD005374 | XKR8 |
| AMEX60DD030008 | NR4A1 |
| AMEX60DD024870 | CIPC |
| AMEX60DD031955 | LOC115080749[nr] |
| AMEX60DD032382 | WWOX[nr] |
| AMEX60DDU001036160 | LOC108264080[nr] |
| AMEX60DD047703 | LIG4 |
| AMEX60DDU001025344 | AMEX60DDU001025344 |
| AMEX60DD011414 | ATG2B |
| AMEX60DD051299 | LOC115636800[nr]\|GOLIM4[hs] |
| AMEX60DD036935 | AMEX60DD036935 |
| AMEX60DD044814 | AMEX60DD044814 |
| AMEX60DD029729 | STAT6 |
| AMEX60DD023063 | PRDM9 |
| AMEX60DD050857 | NELFB |
| AMEX60DDU001007662 | AMEX60DDU001007662 |
| AMEX60DDU001020474 | AMEX60DDU001020474 |
| AMEX60DD006566 | AMEX60DD006566 |
| AMEX60DD027971 | PHKG2 |
| AMEX60DDU001008988 | MYOCD |
| AMEX60DD023080 | AMEX60DD023080 |
| AMEX60DD002579 | NSD3 |
| AMEX60DD050522 | GAPVD1 |
| AMEX60DDU001033751 | LOC113643164[nr] |
| AMEX60DD005404 | SLFNL1 |
| AMEX60DDU001025523 | AMEX60DDU001025523 |
| AMEX60DD008478 | ZNF3[nr]\|ZNF875[hs] |
| AMEX60DD037748 | CSTF2 |
| AMEX60DD019009 | LOC115100206[nr]\|ZNHIT6[hs] |
| AMEX60DD047831 | DR999_PMT11900[nr]\|AFF3[hs] |
| AMEX60DD022716 | CNOT10 |
| AMEX60DD032187 | AMEX60DD032187 |
| AMEX60DD011515 | IVD |
| AMEX60DD020443 | JMJD8 |

| | |
| --- | --- |
| AMEX60DDU001031984 | LOC112545658[nr] |
| AMEX60DD008372 | GLT8D2 |
| AMEX60DD029598 | TSPAN31 |
| AMEX60DDU001024946 | AMEX60DDU001024946 |
| AMEX60DD037793 | FRMPD3 |
| AMEX60DDU001031816 | AMEX60DDU001031816 |
| AMEX60DDU001021300 | AMEX60DDU001021300 |
| AMEX60DD052864 | SLIT1 |
| AMEX60DD045080 | TRIM2 |
| AMEX60DD040338 | LOC115478329[nr] |
| AMEX60DD038422 | MCUR1.L[nr]\|MCUR1[hs] |
| AMEX60DDU001005529 | AMEX60DDU001005529 |
| AMEX60DDU001036260 | AMEX60DDU001036260 |
| AMEX60DDU001005236 | AMEX60DDU001005236 |
| AMEX60DD009906 | TMUB2 |
| AMEX60DD014147 | XELAEV_18003247MG[nr] |
| AMEX60DDU001025631 | AMEX60DDU001025631 |
| AMEX60DD030014 | AMEX60DD030014 |
| AMEX60DDU001029687 | AMEX60DDU001029687 |
| AMEX60DDU001041069 | AMEX60DDU001041069 |
| AMEX60DDU001026123 | AMEX60DDU001026123 |
| AMEX60DD009415 | AMEX60DD009415 |
| AMEX60DD011371 | CHGA |
| AMEX60DDU001012936 | AMEX60DDU001012936 |
| AMEX60DD042721 | MAN2A1 |
| AMEX60DDU001025985 | AMEX60DDU001025985 |
| AMEX60DD020453 | PMM2 |
| AMEX60DD006152 | PPIE |
| AMEX60DD012073 | STARD9 |
| AMEX60DD046996 | AMEX60DD046996 |
| AMEX60DD024420 | SLC8A2[nr]\|SLC8A3[hs] |
| AMEX60DDU001004551 | C1D |
| AMEX60DD020047 | SZT2 |
| AMEX60DD022965 | LOC100675731[nr]\|PRDM9[hs] |
| AMEX60DDU001013414 | AMEX60DDU001013414 |
| AMEX60DD009727 | AMEX60DD009727 |
| AMEX60DD001958 | LOC115478661[nr]\|CPA3[hs] |
| AMEX60DDU001020054 | AMEX60DDU001020054 |
| AMEX60DDU001029361 | AMEX60DDU001029361 |
| AMEX60DDU001029083 | AMEX60DDU001029083 |
| AMEX60DD027508 | ZSWIM3 |
| AMEX60DD034348 | AMEX60DD034348 |
| AMEX60DDU001010239 | AMEX60DDU001010239 |
| AMEX60DD025169 | ZNHIT2 |
| AMEX60DDU001022045 | LOC106733090[nr] |

| | |
|---|---|
| AMEX60DDU001014368 | AMEX60DDU001014368 |
| AMEX60DDU001023947 | AMEX60DDU001023947 |
| AMEX60DD055192 | HIBCH |
| AMEX60DD028260 | LOC115094144[nr]\|ZNF208[hs] |
| AMEX60DD043569 | AMEX60DD043569 |
| AMEX60DD022702 | TGFBR2 |
| AMEX60DDU001024559 | AMEX60DDU001024559 |
| AMEX60DDU001035330 | AMEX60DDU001035330 |
| AMEX60DDU001021762 | AMEX60DDU001021762 |
| AMEX60DDU001025131 | AMEX60DDU001025131 |
| AMEX60DDU001002084 | AMEX60DDU001002084 |
| AMEX60DD017802 | AMEX60DD017802 |
| AMEX60DD027863 | MXD3[nr] |
| AMEX60DD011000 | SYNE2 |
| AMEX60DD043082 | ISCA1 |
| AMEX60DDU001023486 | AMEX60DDU001023486 |
| AMEX60DDU001009181 | LOC115579399[nr] |
| AMEX60DD015766 | LOC115468190[nr]\|TRIM39-RPP21[hs] |
| AMEX60DD028389 | AMEX60DD028389 |
| AMEX60DD024577 | MAP3K10 |
| AMEX60DD051731 | LOC112547415[nr] |
| AMEX60DD031052 | AMEX60DD031052 |
| AMEX60DD034010 | GRIK2 |
| AMEX60DD012553 | LYPA_23C019876[nr]\|SPEN[hs] |
| AMEX60DD018181 | EDEM3[nr] |
| AMEX60DD013036 | LOC112545658[nr] |
| AMEX60DD016352 | LOC112545658[nr] |
| AMEX60DD008515 | ACTR6 |
| AMEX60DD045060 | AMEX60DD045060 |
| AMEX60DDU001033237 | LOC115396479[nr] |
| AMEX60DD051295 | SSU72[nr] |
| AMEX60DD052224 | LOC115370481[nr]\|HARBI1[hs] |
| AMEX60DD028584 | AMEX60DD028584 |
| AMEX60DD000595 | CIRBP |
| AMEX60DDU001034458 | AMEX60DDU001034458 |
| AMEX60DD025630 | RPL10 |
| AMEX60DD051915 | LOC115095512[nr]\|MTTP[hs] |
| AMEX60DD005638 | AMEX60DD005638 |
| AMEX60DDU001033042 | AMEX60DDU001033042 |
| AMEX60DD003184 | TPRG1 |
| AMEX60DD026367 | D9C73_028124[nr]\|ZNF568[hs] |
| AMEX60DD045966 | CPZ |
| AMEX60DD000659 | PARPI_0014279[nr]\|ANAPC7[hs] |
| AMEX60DDU001010241 | VMD2[nr] |
| AMEX60DD020587 | PDXDC1 |

| | |
|---|---|
| AMEX60DDU001026157 | LOC115088534[nr]\|HARBI1[hs] |
| AMEX60DD002519 | ADGRA2 |
| AMEX60DDU001008316 | AMEX60DDU001008316 |
| AMEX60DDU001012935 | LOC104263700[nr] |
| AMEX60DD037846 | LOC100092268[nr]\|ZNF583[hs] |
| AMEX60DDU001021354 | AMEX60DDU001021354 |
| AMEX60DDU001034172 | PARPI_0013120[nr] |
| AMEX60DDU001010872 | LOC112543511[nr] |
| AMEX60DD047835 | AMEX60DD047835 |
| AMEX60DD038923 | LGALS3[nr] |
| AMEX60DD021537 | HBZ[hs] |
| AMEX60DD000435 | AMEX60DD000435 |
| AMEX60DDU001038312 | AMEX60DDU001038312 |
| AMEX60DD030632 | LOC102382988[nr]\|COX10[hs] |
| AMEX60DD027862 | PRELID1 |
| AMEX60DD043029 | B3GALNT2[hs] |
| AMEX60DD005258 | EOD39_21156[nr] |
| AMEX60DD025567 | PLXNB3 |
| AMEX60DD000724 | LOC102733047[nr]\|USP30[hs] |
| AMEX60DD006770 | SSPN |
| AMEX60DD032975 | AMEX60DD032975 |
| AMEX60DDU001031901 | LOC112547415[nr] |
| AMEX60DD005620 | NHE1[nr]\|SLC9A1[hs] |
| AMEX60DD017038 | AMEX60DD017038 |
| AMEX60DD017497 | CMIP |
| AMEX60DDU001019377 | LOC114595149[nr] |
| AMEX60DD002015 | SLC16A14 |
| AMEX60DD024300 | LOC114595149[nr] |
| AMEX60DD027960 | PUS3 |
| AMEX60DDU001023734 | AMEX60DDU001023734 |
| AMEX60DD006314 | FRMD4A |
| AMEX60DD046337 | LOC115466189[nr] |
| AMEX60DDU001022652 | AMEX60DDU001022652 |
| AMEX60DD017729 | CHD9 |
| AMEX60DDU001038729 | PARPI_0015651[nr] |
| AMEX60DD009427 | VH10.33Y[nr] |
| AMEX60DD039367 | CDH7 |
| AMEX60DD003916 | SEMA7A[nr] |
| AMEX60DD012831 | LOC115077847[nr]\|ATP13A3[hs] |
| AMEX60DD014783 | IFIH1 |
| AMEX60DD015235 | CENPN |
| AMEX60DD006198 | AMEX60DD006198 |
| AMEX60DDU001009321 | AMEX60DDU001009321 |
| AMEX60DD052389 | LOC102373175[nr]\|PADI1[hs] |
| AMEX60DD045135 | CTSO.L[nr]\|CTSO[hs] |

| | |
|---|---|
| AMEX60DDU001014699 | MDH2 |
| AMEX60DD030235 | LOC115079990[nr]\|PCDHGA5[hs] |
| AMEX60DD001518 | AMEX60DD001518 |
| AMEX60DD053117 | AMEX60DD053117 |
| AMEX60DDU001033496 | PARPI_0022908[nr] |
| AMEX60DD001418 | PCNA.L[nr] |
| AMEX60DDU001004656 | LOC115371064[nr] |
| AMEX60DD040122 | AMEX60DD040122 |
| AMEX60DD043457 | AMEX60DD043457 |
| AMEX60DDU001026532 | AMEX60DDU001026532 |
| AMEX60DD022047 | ERBB1[nr]\|EGFR[hs] |
| AMEX60DD024776 | BLOC1S3 |
| AMEX60DD041390 | AMEX60DD041390 |
| AMEX60DD043608 | LOC115094349[nr]\|ZNF16[hs] |
| AMEX60DD003897 | STOML1 |
| AMEX60DD052892 | AMEX60DD052892 |
| AMEX60DD039431 | EMILIN2 |
| AMEX60DD015539 | COG4 |
| AMEX60DD011039 | ASPG.L[nr]\|ASPG[hs] |
| AMEX60DD053684 | LOC106530712[nr] |
| AMEX60DD033404 | MYOM2 |
| AMEX60DD040608 | PTP4A3 |
| AMEX60DD035897 | AMEX60DD035897 |
| AMEX60DD001949 | HPS3 |
| AMEX60DD043063 | FBP1 |
| AMEX60DD008577 | CEPT1 |
| AMEX60DDU001015794 | AMEX60DDU001015794 |
| AMEX60DD041695 | PIAS2 |
| AMEX60DDU001006645 | AMEX60DDU001006645 |
| AMEX60DD004862 | OLFML1 |
| AMEX60DDU001042172 | PRDM7[nr]\|ZNF662[hs] |
| AMEX60DD039265 | PTPRM |
| AMEX60DD008045 | LOC115478702[nr]\|CPA1[hs] |
| AMEX60DDU001035682 | AMEX60DDU001035682 |
| AMEX60DD045507 | DR999_PMT01647[nr]\|AASDH[hs] |
| AMEX60DD002959 | R3HCC1 |
| AMEX60DD038099 | SUGCT[nr] |
| AMEX60DDU001023578 | AMEX60DDU001023578 |
| AMEX60DD016434 | LOC100494342[nr] |
| AMEX60DD003913 | AMEX60DD003913 |
| AMEX60DD054994 | FAM117B |
| AMEX60DD048817 | LOC110073857[nr]\|GATD3B[hs] |
| AMEX60DD034549 | EXOC8 |
| AMEX60DD040547 | SLA |
| AMEX60DD006988 | HIPK2 |

| | |
| --- | --- |
| AMEX60DD035658 | FAM161A[nr] |
| AMEX60DDU001032915 | AMEX60DDU001032915 |
| AMEX60DD054192 | LOC103282157[nr]\|RCC1L[hs] |
| AMEX60DD055275 | RFTN2 |
| AMEX60DD009092 | ZC3H11A |
| AMEX60DD006277 | AMEX60DD006277 |
| AMEX60DD007348 | SLC43A3 |
| AMEX60DD028137 | LOC112544609[nr] |
| AMEX60DD035048 | AMEX60DD035048 |
| AMEX60DD033854 | LOC114467934[nr] |
| AMEX60DDU001022291 | LOC115480987[nr] |
| AMEX60DD045456 | FGL1 |
| AMEX60DD049300 | USP12 |
| AMEX60DD027784 | AMEX60DD027784 |
| AMEX60DDU001010386 | LOC112547415[nr] |
| AMEX60DD050313 | PARPI_0027062[nr]\|LRRC8A[hs] |
| AMEX60DD031522 | AMEX60DD031522 |
| AMEX60DD044906 | AMEX60DD044906 |
| AMEX60DDU001002788 | LOC112543511[nr] |
| AMEX60DDU001035005 | D9C73_028124[nr] |
| AMEX60DD007470 | LOC101405634[nr]\|GPR22[hs] |
| AMEX60DDU001024290 | AMEX60DDU001024290 |
| AMEX60DD005586 | AMEX60DD005586 |
| AMEX60DD007385 | LOC115456763[nr] |
| AMEX60DDU001032510 | LOC116039121[nr] |
| AMEX60DD035574 | AKAP12 |
| AMEX60DDU001010123 | PCF11 |
| AMEX60DD007444 | SRPK2 |
| AMEX60DDU001015352 | AMEX60DDU001015352 |
| AMEX60DD002478 | AMEX60DD002478 |
| AMEX60DD001870 | MME |
| AMEX60DD006221 | PHYH.L[nr] |
| AMEX60DDU001004494 | AMEX60DDU001004494 |
| AMEX60DDU001002553 | AMEX60DDU001002553 |
| AMEX60DD044460 | LOC106941852[nr] |
| AMEX60DDU001006360 | AMEX60DDU001006360 |
| AMEX60DD035101 | LOC115464295[nr]\|TTLL2[hs] |
| AMEX60DD054609 | LOC104142817[nr]\|USP32[hs] |
| AMEX60DDU001035672 | AMEX60DDU001035672 |
| AMEX60DD041513 | DPX16_3960[nr]\|STOML2[hs] |
| AMEX60DD014355 | LOC115097902[nr]\|GRAMD2B[hs] |
| AMEX60DDU001004235 | AMEX60DDU001004235 |
| AMEX60DD048407 | AMEX60DD048407 |
| AMEX60DDU001036915 | AMEX60DDU001036915 |
| AMEX60DD017163 | BANP |

| | |
| --- | --- |
| AMEX60DDU001002055 | AMEX60DDU001002055 |
| AMEX60DDU001031949 | AMEX60DDU001031949 |
| AMEX60DD032403 | AMEX60DD032403 |
| AMEX60DD049022 | RB[nr]\|RB1[hs] |
| AMEX60DDU001027399 | AMEX60DDU001027399 |
| AMEX60DD001376 | TGOLN2 |
| AMEX60DD034040 | CEP57L1 |
| AMEX60DD023794 | AMEX60DD023794 |
| AMEX60DDU001031295 | AMEX60DDU001031295 |
| AMEX60DD044003 | LOC102937978[nr]\|HERC3[hs] |
| AMEX60DD017171 | CA5A[nr]\|CA5B[hs] |
| AMEX60DDU001033677 | LOC115072973[nr] |
| AMEX60DD049297 | RASL11A |
| AMEX60DD032798 | D9C73_014587[nr] |
| AMEX60DDU001005465 | AMEX60DDU001005465 |
| AMEX60DD045575 | OCIAD1 |
| AMEX60DD035564 | DR999_PMT09162[nr]\|LRP11[hs] |
| AMEX60DD054613 | PPM1D |
| AMEX60DD043989 | LOC115461024[nr]\|HSD17B13[hs] |
| AMEX60DD011235 | GALC |
| AMEX60DD047960 | REPS2 |
| AMEX60DDU001018593 | AMEX60DDU001018593 |
| AMEX60DDU001000326 | AMEX60DDU001000326 |
| AMEX60DD026951 | SLCO4A1 |
| AMEX60DD030937 | DR999_PMT12839[nr]\|FADS6[hs] |
| AMEX60DD029239 | AMEX60DD029239 |
| AMEX60DDU001002389 | AMEX60DDU001002389 |
| AMEX60DD053834 | USP2 |
| AMEX60DD002973 | AMEX60DD002973 |
| AMEX60DD022321 | ICA1 |
| AMEX60DD006213 | ECHDC3[nr] |
| AMEX60DDU001006118 | D9C73_028124[nr] |
| AMEX60DD025657 | GRIPAP1 |
| AMEX60DDU001010164 | AMEX60DDU001010164 |
| AMEX60DD038033 | NPSR1 |
| AMEX60DDU001007594 | AMEX60DDU001007594 |
| AMEX60DDU001036699 | AMEX60DDU001036699 |
| AMEX60DD056698 | LOC114789697[nr]\|ZNF420[hs] |
| AMEX60DD056099 | SLC49A4 |
| AMEX60DDU001018359 | AMEX60DDU001018359 |
| AMEX60DD046185 | AMEX60DD046185 |
| AMEX60DDU001007068 | ROHU_019343[nr]\|ENV[hs] |
| AMEX60DD054865 | RSKR[nr] |
| AMEX60DD024263 | AMEX60DD024263 |
| AMEX60DD025017 | SART1 |

| | |
|---|---|
| AMEX60DDU001037714 | AMEX60DDU001037714 |
| AMEX60DD042366 | LOC104513452[nr]\|SV2C[hs] |
| AMEX60DDU001019780 | AMEX60DDU001019780 |
| AMEX60DD056298 | AMEX60DD056298 |
| AMEX60DD006280 | MLC1 |
| AMEX60DDU001006639 | AMEX60DDU001006639 |
| AMEX60DDU001007491 | AMEX60DDU001007491 |
| AMEX60DD051480 | IGSF21 |
| AMEX60DD031461 | HGS |
| AMEX60DDU001030330 | GSONMT00027580001[nr]\|LOC340211[hs] |
| AMEX60DD051108 | AGTRAP[nr] |
| AMEX60DD047367 | AMEX60DD047367 |
| AMEX60DDU001037469 | LOC112547415[nr] |
| AMEX60DD003752 | FBN1 |
| AMEX60DDU001032577 | FBN1 |
| AMEX60DDU001008391 | AMEX60DDU001008391 |
| AMEX60DD013002 | LOC105031478[nr] |
| AMEX60DD053931 | AMEX60DD053931 |
| AMEX60DD051492 | KIF17 |
| AMEX60DD052578 | PPP1R3C |
| AMEX60DD026821 | LRRC23 |
| AMEX60DDU001028597 | LOC115823720[nr] |
| AMEX60DD017180 | FBXO31 |
| AMEX60DD039432 | SMCHD1[nr] |
| AMEX60DD000365 | AMEX60DD000365 |
| AMEX60DD027087 | RTEL1 |
| AMEX60DD045897 | CRMP1 |
| AMEX60DD003495 | AMEX60DD003495 |
| AMEX60DDU001019901 | RPL37A[hs] |
| AMEX60DDU001030413 | MLLT3 |
| AMEX60DD048977 | LOC102930499[nr] |
| AMEX60DD045627 | SLC30A9 |
| AMEX60DD018112 | AMEX60DD018112 |
| AMEX60DDU001021377 | NAP1L1.S[nr] |
| AMEX60DD033021 | LOC115370421[nr] |
| AMEX60DD056714 | LOC102932778[nr]\|ZNF420[hs] |
| AMEX60DDU001014534 | AMEX60DDU001014534 |
| AMEX60DDU001000757 | ASZ78_010583[nr] |
| AMEX60DDU001024085 | E1301_TTI003913[nr] |
| AMEX60DD006310 | DOCK4 |
| AMEX60DD039652 | MAPRE2 |
| AMEX60DDU001034063 | AMEX60DDU001034063 |
| AMEX60DDU001032796 | AMEX60DDU001032796 |
| AMEX60DD000589 | AMEX60DD000589 |
| AMEX60DD049887 | AMEX60DD049887 |

| | |
|---|---|
| AMEX60DD007323 | AIP |
| AMEX60DD034110 | AMEX60DD034110 |
| AMEX60DD028275 | HSD3B7[nr] |
| AMEX60DD054650 | RNFT1 |
| AMEX60DD032556 | KRTCAP3 |
| AMEX60DDU001038331 | AMEX60DDU001038331 |
| AMEX60DDU001022446 | LOC112543511[nr] |
| AMEX60DD004918 | MPPED2 |
| AMEX60DDU001006676 | AMEX60DDU001006676 |
| AMEX60DDU001013803 | AMEX60DDU001013803 |
| AMEX60DD019879 | ZSWIM5 |
| AMEX60DDU001021123 | M91_18395[nr] |
| AMEX60DD020866 | LOC115476065[nr]\|HEXD[hs] |
| AMEX60DDU001027014 | AMEX60DDU001027014 |
| AMEX60DDU001005205 | LOC115418094[nr]\|ERVW-1[hs] |
| AMEX60DD010352 | GABBR1 |
| AMEX60DDU001003574 | AMEX60DDU001003574 |
| AMEX60DDU001038402 | PPP1R36.L[nr]\|PPP1R36[hs] |
| AMEX60DD002732 | SAP130 |
| AMEX60DDU001041932 | LOC115117209[nr] |
| AMEX60DD022283 | TMEM196 |
| AMEX60DD035652 | AMEX60DD035652 |
| AMEX60DDU001038440 | LOC114645493[nr] |
| AMEX60DD050075 | LOC115091730[nr]\|FHDC1[hs] |
| AMEX60DDU001006232 | AMEX60DDU001006232 |
| AMEX60DD007771 | NAP1L1 |
| AMEX60DDU001011087 | AMEX60DDU001011087 |
| AMEX60DD012213 | EAPP |
| AMEX60DD018170 | AMEX60DD018170 |
| AMEX60DD024236 | AMT |
| AMEX60DD028105 | AMEX60DD028105 |
| AMEX60DDU001009106 | AMEX60DDU001009106 |
| AMEX60DDU001039635 | AMEX60DDU001039635 |
| AMEX60DD031351 | RNF213 |
| AMEX60DDU001039151 | AMEX60DDU001039151 |
| AMEX60DDU001015068 | AMEX60DDU001015068 |
| AMEX60DD043640 | LOC115094349[nr]\|ZKSCAN1[hs] |
| AMEX60DDU001014621 | AMEX60DDU001014621 |
| AMEX60DDU001014667 | AMEX60DDU001014667 |
| AMEX60DD011264 | SEL1L |
| AMEX60DDU001011428 | AMEX60DDU001011428 |
| AMEX60DDU001023704 | LOC102461666[nr] |
| AMEX60DDU001037596 | AMEX60DDU001037596 |
| AMEX60DD014334 | MRPL54 |
| AMEX60DDU001019088 | LOC102367500[nr] |

| | |
|---|---|
| AMEX60DD053482 | LOC115166400[nr]\|LOC107986217[hs] |
| AMEX60DD026918 | LOC115370421[nr] |
| AMEX60DD055879 | EPC2 |
| AMEX60DDU001020060 | EPOP |
| AMEX60DD001240 | ANKRD39 |
| AMEX60DDU001018286 | AMEX60DDU001018286 |
| AMEX60DDU001005372 | AMEX60DDU001005372 |
| AMEX60DD007890 | AMEX60DD007890 |
| AMEX60DDU001000287 | AMEX60DDU001000287 |
| AMEX60DD053486 | CLMP |
| AMEX60DD023653 | SFMBT1 |
| AMEX60DD048337 | AMEX60DD048337 |
| AMEX60DDU001005807 | AMEX60DDU001005807 |
| AMEX60DD024841 | NOVA2[nr]\|NOVA1[hs] |
| AMEX60DD015739 | AMEX60DD015739 |
| AMEX60DDU001015866 | PRO-POL-DUTPASE[nr]\|FLJ45337[hs] |
| AMEX60DD045673 | FAM114A1 |
| AMEX60DD049190 | AMEX60DD049190 |
| AMEX60DD010781 | LOC102350461[nr]\|ZBTB22[hs] |
| AMEX60DD047645 | DR999_PMT07807[nr] |
| AMEX60DD035016 | AMD1[nr] |
| AMEX60DDU001013721 | AMEX60DDU001013721 |
| AMEX60DD051795 | SRGN[nr] |
| AMEX60DD001087 | LOC115816455[nr] |
| AMEX60DDU001038042 | AMEX60DDU001038042 |
| AMEX60DD050183 | LOC114595130[nr]\|ZNF850[hs] |
| AMEX60DDU001027158 | LOC114595149[nr] |
| AMEX60DD003665 | DNAAF4 |
| AMEX60DD046196 | PTPRA |
| AMEX60DD031444 | AMEX60DD031444 |
| AMEX60DD030616 | AMEX60DD030616 |
| AMEX60DD017334 | AMEX60DD017334 |
| AMEX60DD026296 | VMO1 |
| AMEX60DD006407 | ORC5 |
| AMEX60DD045508 | CRACD |
| AMEX60DD017021 | COG8 |
| AMEX60DD009498 | LOC115077145[nr]\|DHRS4[hs] |
| AMEX60DD015413 | CPNE2 |
| AMEX60DDU001016150 | AMEX60DDU001016150 |
| AMEX60DD026430 | LOC102561650[nr] |
| AMEX60DD036488 | POLH |
| AMEX60DD021675 | LARP4B |
| AMEX60DD031409 | C1QTNF1 |
| AMEX60DD010547 | AMEX60DD010547 |
| AMEX60DD028910 | AMEX60DD028910 |

| | |
| --- | --- |
| AMEX60DDU001000608 | AMEX60DDU001000608 |
| AMEX60DDU001012123 | LOC115073493[nr] |
| AMEX60DD044522 | LOC108706699[nr] |
| AMEX60DDU001026755 | AMEX60DDU001026755 |
| AMEX60DD029409 | LOC115094349[nr]\|ZNF8[hs] |
| AMEX60DD002222 | DTYMK[nr] |
| AMEX60DD049080 | NUFIP1 |
| AMEX60DD035875 | AMEX60DD035875 |
| AMEX60DD044456 | AMEX60DD044456 |
| AMEX60DDU001034204 | AMEX60DDU001034204 |
| AMEX60DDU001037806 | LOC102447707[nr] |
| AMEX60DD017298 | MYBPC2 |
| AMEX60DD033077 | E1301_TTI023775[nr] |
| AMEX60DD050434 | AAES_10130[nr]\|GTF3C4[hs] |
| AMEX60DDU001004168 | BLK[nr]\|HCK[hs] |
| AMEX60DDU001026675 | ZNF432[nr]\|ZNF84[hs] |
| AMEX60DD042733 | TMEM232 |
| AMEX60DD042734 | TMEM232 |
| AMEX60DD024009 | LOC104260419[nr]\|SYN2[hs] |
| AMEX60DDU001039710 | AMEX60DDU001039710 |
| AMEX60DDU001016331 | AMEX60DDU001016331 |
| AMEX60DD024035 | GP9 |
| AMEX60DD032051 | AMEX60DD032051 |
| AMEX60DD048350 | LOC115080644[nr]\|ZNF583[hs] |
| AMEX60DD036704 | LOC107118651[nr]\|ZNF300[hs] |
| AMEX60DD029521 | AMEX60DD029521 |
| AMEX60DDU001006157 | DR999_PMT09825[nr] |
| AMEX60DD038618 | PIGN |
| AMEX60DD006520 | CNOT2 |
| AMEX60DDU001009299 | LOC112945942[nr]\|MIF[hs] |
| AMEX60DDU001038276 | AMEX60DDU001038276 |
| AMEX60DD046729 | LOC109200410[nr] |
| AMEX60DDU001018770 | LOC108784099[nr]\|HARBI1[hs] |
| AMEX60DD043772 | AMEX60DD043772 |
| AMEX60DD048448 | LOC112125929[nr]\|DMD[hs] |
| AMEX60DDU001038125 | LOC115383145[nr] |
| AMEX60DD033810 | SMIM8 |
| AMEX60DDU001008680 | AMEX60DDU001008680 |
| AMEX60DD051548 | AKR7A2[nr]\|AKR7L[hs] |
| AMEX60DD036467 | AMEX60DD036467 |
| AMEX60DD017226 | AMEX60DD017226 |
| AMEX60DD053079 | XPNPEP1 |
| AMEX60DDU001009725 | LOC101595094[nr]\|ZNF268[hs] |
| AMEX60DDU001022158 | AMEX60DDU001022158 |
| AMEX60DD008170 | CELF2 |

| | |
|---|---|
| AMEX60DDU001025495 | AMEX60DDU001025495 |
| AMEX60DD053896 | LOC115194761[nr] |
| AMEX60DDU001006369 | AMEX60DDU001006369 |
| AMEX60DD005402 | CTPS1 |
| AMEX60DD011160 | ERG28 |
| AMEX60DD054623 | AMEX60DD054623 |
| AMEX60DD035698 | DR999_PMT08359[nr]\|GZF1[hs] |
| AMEX60DDU001004379 | RMDN2 |
| AMEX60DDU001026771 | AMEX60DDU001026771 |
| AMEX60DDU001002967 | AMEX60DDU001002967 |
| AMEX60DD045436 | DR999_PMT01272[nr]\|SYNJ2BP[hs] |
| AMEX60DD034319 | FBXO30 |
| AMEX60DD029170 | ZC3H7B |
| AMEX60DD019680 | AMEX60DD019680 |
| AMEX60DDU001029851 | LOC115388170[nr] |
| AMEX60DD042054 | AMEX60DD042054 |
| AMEX60DDU001017798 | LOC114645493[nr]\|FLJ45337[hs] |
| AMEX60DD044636 | LOC113837993[nr] |
| AMEX60DDU001030129 | AMEX60DDU001030129 |
| AMEX60DD024013 | DR999_PMT00780[nr]\|TSEN2[hs] |
| AMEX60DD029741 | SHMT2.S[nr]\|SHMT2[hs] |
| AMEX60DD048247 | CHAMP1[nr]\|KIAA1802[hs] |
| AMEX60DD039974 | LOC114054143[nr]\|HEY1[hs] |
| AMEX60DD016751 | GPI |
| AMEX60DDU001017066 | AMEX60DDU001017066 |
| AMEX60DDU001004202 | LOC106702273[nr]\|ERV3-1[hs] |
| AMEX60DD021862 | ACBD5 |
| AMEX60DDU001040484 | AMEX60DDU001040484 |
| AMEX60DD040819 | HSF1 |
| AMEX60DD018164 | ALDH9A1 |
| AMEX60DDU001029420 | AMEX60DDU001029420 |
| AMEX60DD052579 | PPP1R3C |
| AMEX60DD030927 | AMEX60DD030927 |
| AMEX60DD030836 | SRP68 |
| AMEX60DDU001035989 | AMEX60DDU001035989 |
| AMEX60DD014715 | AMEX60DD014715 |
| AMEX60DD022710 | DYNC1LI1 |
| AMEX60DD008583 | ELAPOR1 |
| AMEX60DD034095 | BVES.L[nr]\|BVES[hs] |
| AMEX60DDU001025763 | AMEX60DDU001025763 |
| AMEX60DDU001014255 | AMEX60DDU001014255 |
| AMEX60DD029087 | PCNP |
| AMEX60DD024008 | AMEX60DD024008 |
| AMEX60DDU001013302 | AMEX60DDU001013302 |
| AMEX60DDU001001471 | AMEX60DDU001001471 |

| | |
|---|---|
| AMEX60DD035462 | AMEX60DD035462 |
| AMEX60DD049773 | ARHGEF17 |
| AMEX60DD033607 | SLC17A5 |
| AMEX60DD008276 | HAL |
| AMEX60DD036690 | LOC100618834[nr]\|ZNF84[hs] |
| AMEX60DDU001001687 | AMEX60DDU001001687 |
| AMEX60DD002951 | AMEX60DD002951 |
| AMEX60DDU001012785 | E1301_TTI022950[nr] |
| AMEX60DD053010 | NEURL1 |
| AMEX60DD029282 | LOC102351810[nr]\|HARBI1[hs] |
| AMEX60DDU001005839 | LOC103767933[nr]\|CCDC88A[hs] |
| AMEX60DDU001027562 | LOC102461666[nr] |
| AMEX60DD041612 | DLA_IT02320[nr] |
| AMEX60DD044247 | AMEX60DD044247 |
| AMEX60DD045417 | FAM149A |
| AMEX60DD049956 | LOC115091745[nr]\|ANKRD50[hs] |
| AMEX60DDU001032799 | AMEX60DDU001032799 |
| AMEX60DD056363 | STK16 |
| AMEX60DDU001037505 | AMEX60DDU001037505 |
| AMEX60DD018679 | FAM163A |
| AMEX60DD056257 | LOC115474785[nr]\|KRT18[hs] |
| AMEX60DD005330 | AMEX60DD005330 |
| AMEX60DD030713 | HEXD |
| AMEX60DD052820 | SFRP5.L[nr]\|SFRP5[hs] |
| AMEX60DD045626 | LOC102347430[nr] |
| AMEX60DDU001039301 | AMEX60DDU001039301 |
| AMEX60DD047483 | DKFZP469M1232[nr]\|ADD3[hs] |
| AMEX60DD006271 | MAPK12 |
| AMEX60DD003269 | AMEX60DD003269 |
| AMEX60DDU001012213 | SLC25A43 |
| AMEX60DD011878 | LOC115478066[nr]\|KCNK16[hs] |
| AMEX60DD002524 | LOC102930758[nr]\|PRLHR[hs] |
| AMEX60DD031101 | POLG2[nr] |
| AMEX60DD032060 | AMEX60DD032060 |
| AMEX60DD038554 | DROSHA |
| AMEX60DD016353 | AMEX60DD016353 |
| AMEX60DD002167 | DOCK10 |
| AMEX60DDU001012757 | AMEX60DDU001012757 |
| AMEX60DDU001000516 | AMEX60DDU001000516 |
| AMEX60DD045539 | KIT[hs] |
| AMEX60DD043801 | LOC115361035[nr] |
| AMEX60DD049156 | COG6 |
| AMEX60DD007282 | UNC93B1 |
| AMEX60DD006663 | MGST1[hs] |
| AMEX60DD001919 | PARPI_0000414[nr]\|MINDY4B[hs] |

| | |
|---|---|
| AMEX60DD003214 | ATXN3 |
| AMEX60DD029523 | CALCOCO1 |
| AMEX60DD014167 | UPF1 |
| AMEX60DD050666 | GPSM1 |
| AMEX60DDU001033969 | LOC106703295[nr] |
| AMEX60DDU001010981 | AMEX60DDU001010981 |
| AMEX60DDU001021034 | AMEX60DDU001021034 |
| AMEX60DD024107 | AMEX60DD024107 |
| AMEX60DDU001033706 | AMEX60DDU001033706 |
| AMEX60DD023580 | BHLHE40 |
| AMEX60DDU001042139 | COI |
| AMEX60DD030943 | GRIN2C |
| AMEX60DD050938 | DR999_PMT17066[nr] |
| AMEX60DDU001032942 | AMEX60DDU001032942 |
| AMEX60DD048846 | DIS3 |
| AMEX60DDU001025518 | LOC112543511[nr] |
| AMEX60DD021907 | COMMD3 |
| AMEX60DD017815 | HCFC1[nr] |
| AMEX60DD046591 | PRDM9[nr]\|ZNF432[hs] |
| AMEX60DD010229 | MRPL45 |
| AMEX60DDU001011710 | AMEX60DDU001011710 |
| AMEX60DDU001017509 | UY3_00081[nr] |
| AMEX60DD052620 | RBP4 |
| AMEX60DD013009 | TNFSF13 |
| AMEX60DDU001038086 | AMEX60DDU001038086 |
| AMEX60DD023367 | HMCES |
| AMEX60DDU001006573 | AMEX60DDU001006573 |
| AMEX60DD046945 | LRRC58 |
| AMEX60DDU001012586 | LRRC8B[hs] |
| AMEX60DDU001001010 | AMEX60DDU001001010 |
| AMEX60DDU001026967 | AMEX60DDU001026967 |
| AMEX60DDU001038872 | AMEX60DDU001038872 |
| AMEX60DD030362 | SPDL1.S[nr]\|SPDL1[hs] |
| AMEX60DD038639 | VPS4B |
| AMEX60DD021761 | LOC113476411[nr] |
| AMEX60DD038767 | SEMA5A[hs] |
| AMEX60DD020420 | AMEX60DD020420 |
| AMEX60DD021661 | WDR60[nr]\|DYNC2I1[hs] |
| AMEX60DD003272 | LOC109072201[nr]\|ZNF3[hs] |
| AMEX60DDU001009925 | AMEX60DDU001009925 |
| AMEX60DD003334 | TTLL6[nr] |
| AMEX60DDU001021206 | AMEX60DDU001021206 |
| AMEX60DD020861 | LOC115075660[nr]\|CASKIN1[hs] |
| AMEX60DD018224 | LOC115472153[nr]\|MRPS14[hs] |
| AMEX60DDU001010639 | AMEX60DDU001010639 |

| | |
|---|---|
| AMEX60DDU001002614 | AMEX60DDU001002614 |
| AMEX60DD048498 | GEMIN8 |
| AMEX60DD027177 | LOC112107284[nr]\|BPI[hs] |
| AMEX60DD013568 | CNN2 |
| AMEX60DD032250 | ZNF879 |
| AMEX60DD045934 | AMEX60DD045934 |
| AMEX60DD008534 | AMEX60DD008534 |
| AMEX60DD054379 | RAD51D |
| AMEX60DD010848 | AMME-DAB[nr]\|HLA-DRB1[hs] |
| AMEX60DDU001022186 | AMEX60DDU001022186 |
| AMEX60DDU001024809 | AMEX60DDU001024809 |
| AMEX60DD047702 | ABHD13 |
| AMEX60DDU001037363 | AMEX60DDU001037363 |
| AMEX60DD008146 | KIN |
| AMEX60DD024110 | CACNA2D2 |
| AMEX60DDU001009341 | AMEX60DDU001009341 |
| AMEX60DDU001040509 | AMEX60DDU001040509 |
| AMEX60DD004580 | RIC8A |
| AMEX60DD053776 | AMEX60DD053776 |
| AMEX60DD046306 | LOC103105273[nr]\|ZNF420[hs] |
| AMEX60DDU001021535 | LOC112545878[nr] |
| AMEX60DD019996 | HPDL[nr] |
| AMEX60DD024521 | LOC115100534[nr]\|CYP2F1[hs] |
| AMEX60DDU001030940 | AMEX60DDU001030940 |
| AMEX60DD041042 | LOC115481433[nr] |
| AMEX60DDU001023306 | AMEX60DDU001023306 |
| AMEX60DD056713 | AMEX60DD056713 |
| AMEX60DD003357 | AMEX60DD003357 |
| AMEX60DD045448 | LOC108790648[nr] |
| AMEX60DD036879 | DPX16_9931[nr] |
| AMEX60DD056336 | DPX16_9931[nr] |
| AMEX60DD017252 | EMC8 |
| AMEX60DD039245 | AMEX60DD039245 |
| AMEX60DD007376 | CTNND1 |
| AMEX60DDU001000267 | AMEX60DDU001000267 |
| AMEX60DD050391 | AIF1L |
| AMEX60DDU001005666 | ABHD17C |
| AMEX60DDU001022724 | AMEX60DDU001022724 |
| AMEX60DDU001013927 | AMEX60DDU001013927 |
| AMEX60DD038266 | SNRNP48 |
| AMEX60DD006479 | CDPF1 |
| AMEX60DD039638 | CCDC178[nr] |
| AMEX60DD051324 | LOC104041225[nr]\|PRKCZ[hs] |
| AMEX60DDU001011669 | AMEX60DDU001011669 |
| AMEX60DD004212 | KLHL25 |

| | |
|---|---|
| AMEX60DD005221 | NEWTHE[nr]\|ASTL[hs] |
| AMEX60DD029981 | WNT10B |
| AMEX60DD031541 | LOC102941353[nr]\|ZNF816[hs] |
| AMEX60DD031450 | TK1 |
| AMEX60DD012039 | MPP5 |
| AMEX60DD022787 | TBC1D5 |
| AMEX60DD032738 | TRIM35 |
| AMEX60DDU001024280 | AMEX60DDU001024280 |
| AMEX60DD007943 | AMEX60DD007943 |
| AMEX60DD028404 | SGF29 |
| AMEX60DD000120 | AMEX60DD000120 |
| AMEX60DD002769 | LOC114644702[nr]\|ATAD1[hs] |
| AMEX60DD000861 | LOC115480570[nr]\|RDH14[hs] |
| AMEX60DDU001000561 | AMEX60DDU001000561 |
| AMEX60DD053517 | LOC105357518[nr] |
| AMEX60DD006873 | AMEX60DD006873 |
| AMEX60DD044007 | HERC6 |
| AMEX60DDU001004487 | LOC102462795[nr] |
| AMEX60DD004951 | LOC101881821[nr]\|LIN7C[hs] |
| AMEX60DD022052 | AMEX60DD022052 |
| AMEX60DDU001032911 | AMEX60DDU001032911 |
| AMEX60DD038906 | TMEM170B |
| AMEX60DDU001011982 | AMEX60DDU001011982 |
| AMEX60DD040755 | PARK7[nr] |
| AMEX60DDU001000070 | LOC106733090[nr] |
| AMEX60DD002018 | AMEX60DD002018 |
| AMEX60DD053974 | LOC114430585[nr] |
| AMEX60DDU001030807 | AMEX60DDU001030807 |
| AMEX60DD007270 | LOC115075247[nr]\|RPH3A[hs] |
| AMEX60DDU001035983 | ASXL3 |
| AMEX60DD028917 | VDAC1[nr] |
| AMEX60DDU001039906 | AMEX60DDU001039906 |
| AMEX60DD044760 | AMEX60DD044760 |
| AMEX60DD002796 | FAM160B2 |
| AMEX60DD028481 | AMEX60DD028481 |
| AMEX60DDU001010265 | AMEX60DDU001010265 |
| AMEX60DDU001006091 | AMEX60DDU001006091 |
| AMEX60DD033602 | CGAS[nr] |
| AMEX60DDU001002333 | LLAP_11189[nr]\|NTNG2[hs] |
| AMEX60DD014021 | LOC115570446[nr]\|SMIM7[hs] |
| AMEX60DD011580 | KLHL28 |
| AMEX60DD019818 | AMEX60DD019818 |
| AMEX60DDU001011044 | LOC112060006[nr] |
| AMEX60DD015996 | LOC115374818[nr] |
| AMEX60DDU001024014 | LOC115424882[nr] |

| | |
| --- | --- |
| AMEX60DDU001014542 | AMEX60DDU001014542 |
| AMEX60DDU001020344 | AMEX60DDU001020344 |
| AMEX60DDU001001903 | AMEX60DDU001001903 |
| AMEX60DD031187 | WIPI1 |
| AMEX60DD051982 | AMEX60DD051982 |
| AMEX60DDU001020342 | AMEX60DDU001020342 |
| AMEX60DD017809 | PDCD2L |
| AMEX60DD013269 | LOC114645493[nr]\|FLJ45337[hs] |
| AMEX60DD051154 | DR999_PMT02760[nr]\|PEX14[hs] |
| AMEX60DDU001027877 | AMEX60DDU001027877 |
| AMEX60DD049265 | UBL3[nr] |
| AMEX60DD046331 | AMEX60DD046331 |
| AMEX60DDU001000304 | AMEX60DDU001000304 |
| AMEX60DDU001039860 | AMEX60DDU001039860 |
| AMEX60DD052640 | MARCHF5 |
| AMEX60DD019941 | GPBP1L1 |
| AMEX60DD051454 | ACOT7 |
| AMEX60DDU001013477 | LOC108698892[nr]\|NYNRIN[hs] |
| AMEX60DDU001038349 | AMEX60DDU001038349 |
| AMEX60DDU001020960 | AMEX60DDU001020960 |
| AMEX60DD006115 | RNF19B |
| AMEX60DD054782 | SPECC1 |
| AMEX60DD013997 | LOC104492140[nr]\|HOMER3[hs] |
| AMEX60DDU001014221 | AMEX60DDU001014221 |
| AMEX60DDU001009582 | E1301_TTI023775[nr] |
| AMEX60DD013116 | AMEX60DD013116 |
| AMEX60DDU001032425 | LOC114664399[nr]\|KCNJ3[hs] |
| AMEX60DDU001006677 | VMD2[nr] |
| AMEX60DD020727 | TRRAP |
| AMEX60DD040459 | TATDN1 |
| AMEX60DD034206 | LOC112547415[nr] |
| AMEX60DD011225 | TTC8 |
| AMEX60DD054237 | MKS1 |
| AMEX60DDU001023869 | AMEX60DDU001023869 |
| AMEX60DD049676 | ANKRD42.L[nr]\|ANKRD42[hs] |
| AMEX60DDU001026408 | LOC115815316[nr] |
| AMEX60DDU001006600 | AMEX60DDU001006600 |
| AMEX60DD004941 | METTL15 |
| AMEX60DDU001002473 | AMEX60DDU001002473 |
| AMEX60DD030150 | AMEX60DD030150 |
| AMEX60DDU001012172 | AMEX60DDU001012172 |
| AMEX60DDU001024972 | AMEX60DDU001024972 |
| AMEX60DDU001000120 | AMEX60DDU001000120 |
| AMEX60DDU001010545 | AMEX60DDU001010545 |
| AMEX60DDU001022443 | AMEX60DDU001022443 |

| | |
| --- | --- |
| AMEX60DD030789 | AMEX60DD030789 |
| AMEX60DDU001015375 | AMEX60DDU001015375 |
| AMEX60DD022896 | LOC114595135[nr]\|ZNF268[hs] |
| AMEX60DD008916 | CTTNBP2NL |
| AMEX60DD011373 | ITPK1[nr] |
| AMEX60DD027698 | STK10 |
| AMEX60DD001223 | ARID5A[hs] |
| AMEX60DD029049 | UBE2D2[nr] |
| AMEX60DDU001033376 | AMEX60DDU001033376 |
| AMEX60DDU001033699 | LOC115460730[nr] |
| AMEX60DDU001033921 | AMEX60DDU001033921 |
| AMEX60DD026090 | ZNF208.L[nr] |
| AMEX60DDU001005038 | AMEX60DDU001005038 |
| AMEX60DD032773 | ZNF395 |
| AMEX60DD011948 | LOC101939148[nr]\|RPAP1[hs] |
| AMEX60DD030800 | CYGB |
| AMEX60DD020097 | ZNF300[nr]\|ZNF268[hs] |
| AMEX60DD047512 | AMEX60DD047512 |
| AMEX60DD031110 | AMEX60DD031110 |
| AMEX60DD038410 | SIRT5 |
| AMEX60DD025620 | AMEX60DD025620 |
| AMEX60DD016918 | CASQ1[hs] |
| AMEX60DDU001033086 | LOC106703684[nr] |
| AMEX60DDU001009524 | AMEX60DDU001009524 |
| AMEX60DD034921 | RNASET2[nr] |
| AMEX60DD042282 | SLC30A5 |
| AMEX60DD002859 | GPAT4 |
| AMEX60DDU001037852 | AKTIP |
| AMEX60DD013804 | AMEX60DD013804 |
| AMEX60DD016316 | LIN7B |
| AMEX60DD027175 | FLNA |
| AMEX60DD050926 | LOC112119665[nr]\|FCN1[hs] |
| AMEX60DDU001003150 | AMEX60DDU001003150 |
| AMEX60DD051700 | LOC113941412[nr] |
| AMEX60DD003141 | LOC115478595[nr]\|TNK2[hs] |
| AMEX60DD039030 | MSANTD3 |
| AMEX60DDU001007430 | AMEX60DDU001007430 |
| AMEX60DDU001040262 | AMEX60DDU001040262 |
| AMEX60DD037858 | LOC101952061[nr]\|TCAF2[hs] |
| AMEX60DDU001000754 | AMEX60DDU001000754 |
| AMEX60DD003915 | SNRPD1[hs] |
| AMEX60DD054966 | LOC115401518[nr] |
| AMEX60DD052250 | RET |
| AMEX60DDU001005680 | XELAEV_18020989MG[nr] |
| AMEX60DD029390 | AMEX60DD029390 |

| | |
|---|---|
| AMEX60DD023411 | AMEX60DD023411 |
| AMEX60DDU001041135 | AMEX60DDU001041135 |
| AMEX60DD053267 | TIAL1 |
| AMEX60DDU001004129 | AMEX60DDU001004129 |
| AMEX60DDU001023604 | LOC102461666[nr] |
| AMEX60DD046504 | AMEX60DD046504 |
| AMEX60DD042988 | NXNL2 |
| AMEX60DD028682 | MANBAL |
| AMEX60DDU001041290 | AMEX60DDU001041290 |
| AMEX60DDU001036899 | LOC106705729[nr] |
| AMEX60DDU001031489 | AMEX60DDU001031489 |
| AMEX60DDU001036429 | AMEX60DDU001036429 |
| AMEX60DD026140 | LOC101603871[nr]\|ZNF19[hs] |
| AMEX60DD013608 | AMEX60DD013608 |
| AMEX60DD019676 | AMEX60DD019676 |
| AMEX60DD021348 | AMEX60DD021348 |
| AMEX60DDU001006781 | LOC115472078[nr]\|SSUH2[hs] |
| AMEX60DD006565 | AMEX60DD006565 |
| AMEX60DD032045 | AMEX60DD032045 |
| AMEX60DD043559 | ENOPH1 |
| AMEX60DD003782 | AMEX60DD003782 |
| AMEX60DDU001008844 | AMEX60DDU001008844 |
| AMEX60DDU001037239 | AMEX60DDU001037239 |
| AMEX60DD010348 | RPS5 |
| AMEX60DDU001015275 | LOC106965298[nr]\|GIN1[hs] |
| AMEX60DDU001006105 | PARPI_0007353[nr] |
| AMEX60DDU001027645 | LOC112547415[nr] |
| AMEX60DD019152 | AMEX60DD019152 |
| AMEX60DD042158 | SETD9 |
| AMEX60DD018261 | ANGPTL1 |
| AMEX60DDU001016817 | E1301_TTI023775[nr]\|LOC340211[hs] |
| AMEX60DDU001013971 | AMEX60DDU001013971 |
| AMEX60DDU001028518 | AMEX60DDU001028518 |
| AMEX60DD050218 | AMEX60DD050218 |
| AMEX60DD018594 | SMG7 |
| AMEX60DDU001037730 | AMEX60DDU001037730 |
| AMEX60DD053203 | AMEX60DD053203 |
| AMEX60DD001169 | LOC101590776[nr] |
| AMEX60DDU001009482 | AMEX60DDU001009482 |
| AMEX60DDU001040508 | AMEX60DDU001040508 |
| AMEX60DDU001016233 | VMD2[nr] |
| AMEX60DD028707 | LOC115097283[nr]\|CMKLR1[hs] |
| AMEX60DDU001039497 | AMEX60DDU001039497 |
| AMEX60DD006555 | AMEX60DD006555 |
| AMEX60DD007468 | HBP1 |

| | |
|---|---|
| AMEX60DDU001012445 | AMEX60DDU001012445 |
| AMEX60DDU001021794 | AMEX60DDU001021794 |
| AMEX60DD036556 | AMEX60DD036556 |
| AMEX60DD003034 | AMEX60DD003034 |
| AMEX60DD003661 | NEDD4 |
| AMEX60DDU001029837 | AMEX60DDU001029837 |
| AMEX60DD029524 | AMEX60DD029524 |
| AMEX60DDU001039770 | AMEX60DDU001039770 |
| AMEX60DDU001038935 | AMEX60DDU001038935 |
| AMEX60DDU001025771 | AMEX60DDU001025771 |
| AMEX60DD052902 | BTRC |
| AMEX60DD044163 | AMEX60DD044163 |
| AMEX60DDU001042189 | AMEX60DDU001042189 |
| AMEX60DDU001004666 | AMEX60DDU001004666 |
| AMEX60DD026306 | FAM131B |
| AMEX60DD044739 | AMEX60DD044739 |
| AMEX60DD056804 | LOC114789697[nr]\|ZNF544[hs] |
| AMEX60DDU001035262 | AMEX60DDU001035262 |
| AMEX60DD009012 | RAB7B |
| AMEX60DD030508 | LOC108799222[nr] |
| AMEX60DD021710 | PITRM1 |
| AMEX60DDU001015416 | AMEX60DDU001015416 |
| AMEX60DDU001020674 | AMEX60DDU001020674 |
| AMEX60DD014873 | AMEX60DD014873 |
| AMEX60DD049317 | LOC101343725[nr]\|AMER2[hs] |
| AMEX60DD013192 | COPS6 |
| AMEX60DD018169 | MGST3[hs] |
| AMEX60DDU001027231 | AMEX60DDU001027231 |
| AMEX60DD025524 | AMEX60DD025524 |
| AMEX60DD040444 | ANXA13 |
| AMEX60DD023694 | FGD3 |
| AMEX60DDU001038057 | AMEX60DDU001038057 |
| AMEX60DD020986 | CFP[nr] |
| AMEX60DDU001017391 | AMEX60DDU001017391 |
| AMEX60DD050480 | LOC103623087[nr] |
| AMEX60DDU001034744 | AMEX60DDU001034744 |
| AMEX60DD050944 | EXD3 |
| AMEX60DDU001004091 | AMEX60DDU001004091 |
| AMEX60DDU001015899 | AMEX60DDU001015899 |
| AMEX60DDU001030821 | AMEX60DDU001030821 |
| AMEX60DDU001013351 | AMEX60DDU001013351 |
| AMEX60DD000962 | LOC115100538[nr] |
| AMEX60DDU001014808 | AMEX60DDU001014808 |
| AMEX60DD041626 | CELF4[nr] |
| AMEX60DDU001036557 | LOC114569085[nr] |

| | |
| --- | --- |
| AMEX60DDU001030511 | AMEX60DDU001030511 |
| AMEX60DDU001005527 | AMEX60DDU001005527 |
| AMEX60DDU001023042 | AMEX60DDU001023042 |
| AMEX60DD050601 | DAB2IP |
| AMEX60DD010565 | LOC115085847[nr]\|TRIM39[hs] |
| AMEX60DD005785 | AMEX60DD005785 |
| AMEX60DD013032 | NAA38 |
| AMEX60DD021788 | LOC101379440[nr]\|RPL36AP7[hs] |
| AMEX60DD042752 | EPB41L4A |
| AMEX60DD039711 | AAES_47789[nr] |
| AMEX60DD010379 | AMEX60DD010379 |
| AMEX60DDU001013006 | AMEX60DDU001013006 |
| AMEX60DD012310 | AMEX60DD012310 |
| AMEX60DD045665 | WDR19 |
| AMEX60DD004088 | CCNB2 |
| AMEX60DDU001025169 | AMEX60DDU001025169 |
| AMEX60DDU001010276 | UY3_13470[nr] |
| AMEX60DD007316 | RPS6KB2 |
| AMEX60DDU001013816 | LOC106702273[nr]\|ENV[hs] |
| AMEX60DD041763 | SMAD4 |
| AMEX60DD046914 | LOC111947684[nr]\|RTL1[hs] |
| AMEX60DD010980 | DDR1 |
| AMEX60DD047188 | KCNJ6 |
| AMEX60DD009064 | NFASC |
| AMEX60DDU001028437 | LOC112547415[nr] |
| AMEX60DD010018 | PSMC3IP[nr] |
| AMEX60DD027123 | LOC107108375[nr]\|MFSD2A[hs] |
| AMEX60DD030574 | ELAC2 |
| AMEX60DDU001011721 | AMEX60DDU001011721 |
| AMEX60DD031086 | ERN1 |
| AMEX60DD018226 | AMEX60DD018226 |
| AMEX60DD049534 | MTMR2 |
| AMEX60DD045980 | PARPI_0008709[nr]\|PEG10[hs] |
| AMEX60DD038812 | LOC112547415[nr] |
| AMEX60DDU001031766 | AMEX60DDU001031766 |
| AMEX60DD023616 | ROHU_007131[nr] |
| AMEX60DD031237 | ROHU_007131[nr] |
| AMEX60DD035594 | ROHU_007131[nr] |
| AMEX60DD053272 | INPP5F |
| AMEX60DD030939 | FDXR |
| AMEX60DD015033 | AMEX60DD015033 |
| AMEX60DD021277 | DLEC1 |
| AMEX60DD055997 | AMEX60DD055997 |
| AMEX60DD036601 | LOC100851938[nr]\|PRDM9[hs] |
| AMEX60DDU001015599 | AMEX60DDU001015599 |

| | |
| --- | --- |
| AMEX60DDU001008485 | AMEX60DDU001008485 |
| AMEX60DD050509 | AMEX60DD050509 |
| AMEX60DD009237 | LOC104948722[nr]\|AHCYL2[hs] |
| AMEX60DD035018 | RPF2 |
| AMEX60DD050302 | LOC106578194[nr] |
| AMEX60DD003764 | AMEX60DD003764 |
| AMEX60DD033554 | LMBRD1 |
| AMEX60DD009507 | LOC102378743[nr]\|DHRS4L2[hs] |
| AMEX60DDU001023917 | LOC112546943[nr] |
| AMEX60DD050256 | SH2D3C |
| AMEX60DD018175 | HSD17B7 |
| AMEX60DDU001018178 | AMEX60DDU001018178 |
| AMEX60DD042040 | AMEX60DD042040 |
| AMEX60DDU001032077 | LOC112543511[nr] |
| AMEX60DDU001017805 | LOC109204969[nr] |
| AMEX60DD017068 | CHMP1A |
| AMEX60DD026019 | KLHL18 |
| AMEX60DD047880 | ING1 |
| AMEX60DD003765 | FAM227B.L[nr]\|GALK2[hs] |
| AMEX60DDU001016656 | AMEX60DDU001016656 |
| AMEX60DD041624 | CELF4 |
| AMEX60DD007076 | AKR1E2 |
| AMEX60DD009457 | LOC108800713[nr]\|H2AJ[hs] |
| AMEX60DD013565 | POLR2E |
| AMEX60DD054460 | LOC112116049[nr] |
| AMEX60DD043470 | NFIB |
| AMEX60DDU001013074 | AMEX60DDU001013074 |
| AMEX60DD029908 | AMEX60DD029908 |
| AMEX60DD048828 | TBC1D4.L[nr]\|TBC1D4[hs] |
| AMEX60DD044386 | GNG10 |
| AMEX60DDU001030891 | PARPI_0028727[nr] |
| AMEX60DDU001001043 | LOC112547415[nr] |
| AMEX60DD034726 | AMEX60DD034726 |
| AMEX60DD029919 | LOC102366401[nr]\|DTX3L[hs] |
| AMEX60DD054658 | CLTC |
| AMEX60DD031493 | AMEX60DD031493 |
| AMEX60DDU001037602 | AMEX60DDU001037602 |
| AMEX60DDU001004892 | LOC104566903[nr]\|USP45[hs] |
| AMEX60DD012597 | SPEN[nr] |
| AMEX60DDU001007528 | AMEX60DDU001007528 |
| AMEX60DD041932 | GDNF |
| AMEX60DDU001006332 | AMEX60DDU001006332 |
| AMEX60DD020749 | DR999_PMT06304[nr]\|LMF1[hs] |
| AMEX60DDU001003077 | LOC102461666[nr] |
| AMEX60DD002689 | PLEKHB2 |

| | |
|---|---|
| AMEX60DDU001003595 | AMEX60DDU001003595 |
| AMEX60DD011449 | ALDH6A1.L[nr]\|ALDH6A1[hs] |
| AMEX60DDU001037583 | AMEX60DDU001037583 |
| AMEX60DD053152 | TCF7L2 |
| AMEX60DDU001005117 | SAMSN1 |
| AMEX60DD001179 | LZTR1 |
| AMEX60DD053877 | PHLDB1 |
| AMEX60DD048869 | AMEX60DD048869 |
| AMEX60DD006827 | PTHLH |
| AMEX60DD016700 | AMEX60DD016700 |
| AMEX60DD026300 | AMEX60DD026300 |
| AMEX60DD035429 | AMEX60DD035429 |
| AMEX60DD041366 | AMEX60DD041366 |
| AMEX60DD049999 | AMEX60DD049999 |
| AMEX60DDU001025494 | LOC106611447[nr] |
| AMEX60DDU001013253 | AMEX60DDU001013253 |
| AMEX60DD015308 | AMEX60DD015308 |
| AMEX60DD015672 | AMEX60DD015672 |
| AMEX60DD016195 | AMEX60DD016195 |
| AMEX60DD017164 | AMEX60DD017164 |
| AMEX60DD009078 | PLEKHA6 |
| AMEX60DD011790 | ROHU_036599[nr] |
| AMEX60DD004231 | LOC115478356[nr] |
| AMEX60DD013792 | LOC114588282[nr]\|GNA11[hs] |
| AMEX60DD020289 | CREBBP |
| AMEX60DDU001011253 | AMEX60DDU001011253 |
| AMEX60DD009228 | XELAEV_18024563MG[nr] |
| AMEX60DD023688 | NINJ1 |
| AMEX60DDU001015185 | VMD2[nr] |
| AMEX60DD002984 | NEFM |
| AMEX60DD020103 | ZNF436[nr]\|ZNF3[hs] |
| AMEX60DDU001017589 | AMEX60DDU001017589 |
| AMEX60DD044619 | LOC114595149[nr] |
| AMEX60DD054148 | LOC102361187[nr] |
| AMEX60DDU001010553 | LOC112547415[nr] |
| AMEX60DD005903 | LOC115072993[nr] |
| AMEX60DD049250 | RXFP2 |
| AMEX60DD022153 | ACBD7[nr] |
| AMEX60DD031343 | RPTOR |
| AMEX60DD030599 | PIRT |
| AMEX60DD005117 | TRIM44 |
| AMEX60DDU001010915 | AMEX60DDU001010915 |
| AMEX60DD044254 | AMEX60DD044254 |
| AMEX60DD011813 | DMAC2L |
| AMEX60DD051557 | CCDC50[hs] |

| | |
| --- | --- |
| AMEX60DD028569 | PIGU |
| AMEX60DD025767 | PDAP1 |
| AMEX60DD054072 | LOC115456735[nr]\|LGALS9[hs] |
| AMEX60DD006709 | RECQL |
| AMEX60DD004698 | LOC108803740[nr] |
| AMEX60DD045405 | C2H4ORF47[nr]\|C4ORF47[hs] |
| AMEX60DDU001000724 | AMEX60DDU001000724 |
| AMEX60DD020662 | AMEX60DD020662 |
| AMEX60DDU001003341 | AMEX60DDU001003341 |
| AMEX60DDU001008837 | AMEX60DDU001008837 |
| AMEX60DD052399 | MAT1A |
| AMEX60DD050502 | MVB12B |
| AMEX60DD046278 | LOC104408234[nr]\|EXOC6B[hs] |
| AMEX60DDU001000180 | AMEX60DDU001000180 |
| AMEX60DDU001039265 | AMEX60DDU001039265 |
| AMEX60DD006171 | PPT1 |
| AMEX60DD014716 | AMEX60DD014716 |
| AMEX60DDU001005650 | AMEX60DDU001005650 |
| AMEX60DD054011 | SIAE |
| AMEX60DDU001018860 | LOC112546789[nr] |
| AMEX60DD028295 | PYCARD[nr] |
| AMEX60DDU001020478 | AMEX60DDU001020478 |
| AMEX60DDU001021649 | AMEX60DDU001021649 |
| AMEX60DDU001002257 | AMEX60DDU001002257 |
| AMEX60DD041001 | AMEX60DD041001 |
| AMEX60DDU001006811 | AMEX60DDU001006811 |
| AMEX60DDU001017753 | AMEX60DDU001017753 |
| AMEX60DDU001026649 | AMEX60DDU001026649 |
| AMEX60DDU001039930 | LOC106534640[nr]\|ENV[hs] |
| AMEX60DD038784 | MARCHF6 |
| AMEX60DD006024 | LOC115481028[nr]\|KCNQ4[hs] |
| AMEX60DD041217 | LOC109260661[nr]\|ZNF84[hs] |
| AMEX60DD052998 | NT5C2 |
| AMEX60DDU001035968 | AMEX60DDU001035968 |
| AMEX60DD032171 | ALKBH7 |
| AMEX60DD050107 | LOC102358903[nr]\|NSUN7[hs] |
| AMEX60DD049813 | ROHU_026682[nr] |
| AMEX60DD006934 | ATP6V1E1 |
| AMEX60DD054608 | LOC104468308[nr]\|USP32[hs] |
| AMEX60DD024522 | OGDHL |
| AMEX60DDU001024675 | LOC107106312[nr] |
| AMEX60DDU001027726 | AMEX60DDU001027726 |
| AMEX60DDU001021607 | LOC112545447[nr] |
| AMEX60DD033751 | MRAP2 |
| AMEX60DDU001015929 | AMEX60DDU001015929 |

| | |
| --- | --- |
| AMEX60DD024655 | LOC106702022[nr] |
| AMEX60DD006917 | LRTM2 |
| AMEX60DDU001007120 | AMEX60DDU001007120 |
| AMEX60DD035035 | TTL |
| AMEX60DD021055 | LOC115462390[nr]\|TAFA1[hs] |
| AMEX60DDU001013821 | AMEX60DDU001013821 |
| AMEX60DD042784 | KCNN2 |
| AMEX60DD006621 | CD9 |
| AMEX60DDU001039472 | AMEX60DDU001039472 |
| AMEX60DD030348 | RARS1 |
| AMEX60DD011920 | AMEX60DD011920 |
| AMEX60DDU001030727 | AMEX60DDU001030727 |
| AMEX60DD037867 | MARS2 |
| AMEX60DDU001030802 | AMEX60DDU001030802 |
| AMEX60DDU001016841 | LOC106702022[nr] |
| AMEX60DDU001003578 | GSONMT00045911001[nr] |
| AMEX60DDU001024482 | AMEX60DDU001024482 |
| AMEX60DD046585 | AMEX60DD046585 |
| AMEX60DDU001027424 | AMEX60DDU001027424 |
| AMEX60DD050343 | LOC109194407[nr] |
| AMEX60DDU001001129 | RBPMS2 |
| AMEX60DD019413 | NFIA |
| AMEX60DD052481 | CCDC6 |
| AMEX60DDU001032397 | DLG3 |
| AMEX60DDU001041225 | GSONMT00020819001[nr] |
| AMEX60DDU001034977 | AMEX60DDU001034977 |
| AMEX60DDU001022213 | AMEX60DDU001022213 |
| AMEX60DDU001035083 | AMEX60DDU001035083 |
| AMEX60DDU001015534 | AB205_0020800[nr] |
| AMEX60DD013486 | DR999_PMT10686[nr]\|TMEM79[hs] |
| AMEX60DD009959 | SLC35B1 |
| AMEX60DD025873 | LOC115082373[nr]\|PVALB[hs] |
| AMEX60DD037453 | HTATSF1 |
| AMEX60DD035061 | NINL |
| AMEX60DDU001014090 | AMEX60DDU001014090 |
| AMEX60DDU001032286 | AMEX60DDU001032286 |
| AMEX60DDU001002328 | NTNG2.L[nr]\|NTNG2[hs] |
| AMEX60DD003666 | C11H15ORF65[nr]\|C15ORF65[hs] |
| AMEX60DD039238 | AMEX60DD039238 |
| AMEX60DD041145 | ZNF10[nr]\|ZNF268[hs] |
| AMEX60DD042071 | LOC103765111[nr]\|MOCS2[hs] |
| AMEX60DDU001039801 | LOC101948489[nr]\|LOC105373926[hs] |
| AMEX60DD052890 | NPM3 |
| AMEX60DDU001019321 | AMEX60DDU001019321 |
| AMEX60DDU001016053 | AMEX60DDU001016053 |

| | |
|---|---|
| AMEX60DDU001002699 | AMEX60DDU001002699 |
| AMEX60DDU001023864 | AMEX60DDU001023864 |
| AMEX60DDU001001758 | FAM219A |
| AMEX60DD022368 | LOC103054377[nr]\|DYNC1I1[hs] |
| AMEX60DDU001029691 | AMEX60DDU001029691 |
| AMEX60DDU001035717 | GSONMT00027580001[nr]\|LOC340211[hs] |
| AMEX60DDU001031292 | AMEX60DDU001031292 |
| AMEX60DD040185 | OSR2 |
| AMEX60DDU001007478 | AMEX60DDU001007478 |
| AMEX60DD032838 | DR999_PMT08516[nr]\|TRAM2[hs] |
| AMEX60DDU001022246 | AMEX60DDU001022246 |
| AMEX60DD002160 | AMEX60DD002160 |
| AMEX60DD045020 | NR3C2 |
| AMEX60DD040967 | LOC101101875[nr]\|PRDM9[hs] |
| AMEX60DD013430 | LOC109923338[nr]\|MOGAT2[hs] |
| AMEX60DD049779 | LOC113746826[nr] |
| AMEX60DD035271 | HNRNPM[nr] |
| AMEX60DD052478 | AMEX60DD052478 |
| AMEX60DD009815 | VAT1 |
| AMEX60DDU001009670 | AMEX60DDU001009670 |
| AMEX60DDU001031127 | AMEX60DDU001031127 |
| AMEX60DDU001015620 | LOC115460730[nr] |
| AMEX60DDU001022383 | AMEX60DDU001022383 |
| AMEX60DDU001010333 | E1301_TTI003913[nr]\|LOC100130764[hs] |
| AMEX60DD017363 | AMEX60DD017363 |
| AMEX60DD043725 | CCNG2 |
| AMEX60DDU001024285 | AMEX60DDU001024285 |
| AMEX60DD017516 | MPHOSPH6.L[nr]\|MPHOSPH6[hs] |
| AMEX60DD056653 | LOC115824128[nr]\|ZNF850[hs] |
| AMEX60DD025932 | MIEF2 |
| AMEX60DD020034 | LOC103391921[nr] |
| AMEX60DD050928 | TMEM141 |
| AMEX60DD022102 | HACD1[nr] |
| AMEX60DD020095 | LOC101594800[nr]\|ZNF84[hs] |
| AMEX60DD023673 | AMEX60DD023673 |
| AMEX60DD020424 | SPSB3 |
| AMEX60DD047194 | LOC112105531[nr]\|DYRK1A[hs] |
| AMEX60DDU001039251 | AMEX60DDU001039251 |
| AMEX60DDU001022285 | AMEX60DDU001022285 |
| AMEX60DDU001025964 | AMEX60DDU001025964 |
| AMEX60DDU001032221 | AMEX60DDU001032221 |
| AMEX60DD035952 | PREPL |
| AMEX60DD010240 | ARHGAP23[nr] |
| AMEX60DD018410 | OLFML2B[hs] |
| AMEX60DDU001000325 | LOC109200410[nr]\|LOC105373926[hs] |

| | |
|---|---|
| AMEX60DD045289 | GALNT7 |
| AMEX60DDU001017607 | AMEX60DDU001017607 |
| AMEX60DDU001003516 | LOC112843956[nr] |
| AMEX60DD054064 | RPAIN |
| AMEX60DD050557 | DENND1A |
| AMEX60DD047660 | MID1IP1 |
| AMEX60DD054571 | AMEX60DD054571 |
| AMEX60DD033740 | SNAP91 |
| AMEX60DDU001021783 | CCDC57[nr] |
| AMEX60DD014351 | HMG20B |
| AMEX60DDU001008349 | AMEX60DDU001008349 |
| AMEX60DD028888 | LOC115079581[nr]\|SLC22A5[hs] |
| AMEX60DD018262 | AMEX60DD018262 |
| AMEX60DDU001031565 | AMEX60DDU001031565 |
| AMEX60DDU001031672 | AMEX60DDU001031672 |
| AMEX60DD014507 | AMEX60DD014507 |
| AMEX60DDU001014643 | AMEX60DDU001014643 |
| AMEX60DD006265 | ORF2P[nr] |
| AMEX60DD003864 | FD755_019491[nr] |
| AMEX60DD041885 | PRLR |
| AMEX60DD054313 | PHKG1 |
| AMEX60DDU001013729 | AMEX60DDU001013729 |
| AMEX60DD046404 | EBF4[nr]\|EBF3[hs] |
| AMEX60DDU001012775 | PARPI_0008722[nr]\|HCG_1642748[hs] |
| AMEX60DDU001013543 | AMEX60DDU001013543 |
| AMEX60DDU001016365 | ERVK-19[nr] |
| AMEX60DDU001019446 | AMEX60DDU001019446 |
| AMEX60DDU001004901 | LOC112546789[nr] |
| AMEX60DD017491 | LOC116035795[nr] |
| AMEX60DD026820 | AMEX60DD026820 |
| AMEX60DD029780 | ARHGEF25[nr] |
| AMEX60DDU001008112 | LOC115370421[nr] |
| AMEX60DDU001009644 | GSONMT00045911001[nr] |
| AMEX60DD009722 | AMEX60DD009722 |
| AMEX60DDU001025703 | AMEX60DDU001025703 |
| AMEX60DDU001034995 | AMEX60DDU001034995 |
| AMEX60DD054867 | AMEX60DD054867 |
| AMEX60DD023064 | PRDM7[nr]\|PRDM9[hs] |
| AMEX60DDU001038322 | AMEX60DDU001038322 |
| AMEX60DD012848 | AMEX60DD012848 |
| AMEX60DD005609 | FCN3[nr]\|FCN1[hs] |
| AMEX60DDU001017881 | LOC101944505[nr] |
| AMEX60DDU001011136 | N/A |
| AMEX60DDU001012550 | AMEX60DDU001012550 |
| AMEX60DD052337 | AMEX60DD052337 |

| | |
|---|---|
| AMEX60DD008783 | RPL10A |
| AMEX60DD012396 | LOC115094715[nr]\|ZNF467[hs] |
| AMEX60DD009006 | RASSF5 |
| AMEX60DD024346 | AMEX60DD024346 |
| AMEX60DDU001025674 | LOC101361956[nr]\|PPID[hs] |
| AMEX60DDU001019874 | LOC106702742[nr] |
| AMEX60DD041912 | SLC1A3 |
| AMEX60DDU001026674 | LYPA_23C011652[nr]\|ZNF615[hs] |
| AMEX60DD028889 | AMEX60DD028889 |
| AMEX60DD030110 | LOC115080018[nr]\|ZP4[hs] |
| AMEX60DD009050 | NUAK2 |
| AMEX60DD047045 | AMEX60DD047045 |
| AMEX60DDU001032836 | LOC107982420[nr]\|RTL1[hs] |
| AMEX60DD051846 | AB205_0129260[nr]\|ZSWIM8[hs] |
| AMEX60DDU001036165 | AMEX60DDU001036165 |
| AMEX60DD050080 | TRIM3 |
| AMEX60DD040725 | LOC115481121[nr]\|CYHR1[hs] |
| AMEX60DD034464 | TMEM178A |
| AMEX60DDU001022965 | AMEX60DDU001022965 |
| AMEX60DD053090 | SMC3[nr] |
| AMEX60DD054936 | PRPF8 |
| AMEX60DD035431 | CCDC85A |
| AMEX60DD019884 | EIF2B3 |
| AMEX60DD042851 | SRFBP1 |
| AMEX60DD052523 | RNLS |
| AMEX60DDU001035111 | LOC108705810[nr] |
| AMEX60DD015994 | AMEX60DD015994 |
| AMEX60DD027512 | PLTP |
| AMEX60DDU001014562 | AMEX60DDU001014562 |
| AMEX60DD004970 | AMEX60DD004970 |
| AMEX60DD044969 | BTF3 |
| AMEX60DDU001041557 | LOC115134013[nr] |
| AMEX60DD049183 | AB205_0156550[nr]\|RFXAP[hs] |
| AMEX60DD036238 | GALNT14 |
| AMEX60DDU001032996 | AMEX60DDU001032996 |
| AMEX60DDU001041776 | LOC106705746[nr]\|LOC105373926[hs] |
| AMEX60DDU001004919 | LOC114595149[nr] |
| AMEX60DD025339 | RPS6KA4[nr]\|RPS6KA5[hs] |
| AMEX60DD023356 | LOC115091217[nr]\|UQCRC1[hs] |
| AMEX60DD011343 | DLK1[nr] |
| AMEX60DDU001003231 | AMEX60DDU001003231 |
| AMEX60DDU001027250 | AMEX60DDU001027250 |
| AMEX60DDU001001571 | AMEX60DDU001001571 |
| AMEX60DD004262 | AMEX60DD004262 |
| AMEX60DDU001011909 | LOC106702273[nr]\|ENV[hs] |

| | |
|---|---|
| AMEX60DDU001039614 | LOC102932778[nr]\|ZNF420[hs] |
| AMEX60DDU001002320 | AMEX60DDU001002320 |
| AMEX60DD043592 | DCTN6[nr] |
| AMEX60DD016357 | AMEX60DD016357 |
| AMEX60DD054948 | MYO1C |
| AMEX60DDU001042044 | AMEX60DDU001042044 |
| AMEX60DDU001034391 | AMEX60DDU001034391 |
| AMEX60DDU001028587 | D9C73_028124[nr] |
| AMEX60DD013816 | LOC108700956[nr]\|MICOS13[hs] |
| AMEX60DDU001033890 | AMEX60DDU001033890 |
| AMEX60DD050221 | LOC114789697[nr]\|ZNF676[hs] |
| AMEX60DD025356 | AMEX60DD025356 |
| AMEX60DDU001025126 | LOC114018864[nr] |
| AMEX60DD045787 | AMEX60DD045787 |
| AMEX60DD035741 | PLCB4 |
| AMEX60DD017427 | PRPF31 |
| AMEX60DD034423 | AMEX60DD034423 |
| AMEX60DD056364 | APAF1 |
| AMEX60DD040480 | NSMCE2 |
| AMEX60DD012544 | AMEX60DD012544 |
| AMEX60DDU001032242 | AMEX60DDU001032242 |
| AMEX60DD055382 | MYL1[hs] |
| AMEX60DDU001006694 | LOC104036727[nr]\|TRPS1[hs] |
| AMEX60DD051995 | LOC114597124[nr]\|TIMM23[hs] |
| AMEX60DD047499 | AMEX60DD047499 |
| AMEX60DD012357 | AMEX60DD012357 |
| AMEX60DD028054 | LOC110159078[nr]\|ZNF615[hs] |
| AMEX60DD010571 | LOC115468252[nr]\|TRIM39[hs] |
| AMEX60DDU001002141 | AMEX60DDU001002141 |
| AMEX60DD009986 | RPL27A |
| AMEX60DD020581 | DR999_PMT11610[nr]\|NDE1[hs] |
| AMEX60DD046726 | N/A |
| AMEX60DD000265 | ESS2 |
| AMEX60DDU001032191 | AMEX60DDU001032191 |
| AMEX60DDU001029265 | AMEX60DDU001029265 |
| AMEX60DD033849 | FAXC[hs] |
| AMEX60DD028483 | AMEX60DD028483 |
| AMEX60DDU001030053 | AMEX60DDU001030053 |
| AMEX60DD029794 | OS9 |
| AMEX60DDU001029632 | LOC116219103[nr] |
| AMEX60DD010286 | STAC2 |
| AMEX60DD051765 | TAFA3[nr]\|TAFA2[hs] |
| AMEX60DD033914 | EPHA7 |
| AMEX60DD025092 | PLCB3 |
| AMEX60DD015917 | AMEX60DD015917 |

| | |
|---|---|
| AMEX60DDU001025942 | LOC115080906[nr] |
| AMEX60DDU001041575 | AMEX60DDU001041575 |
| AMEX60DD020035 | KDM4A |
| AMEX60DD023006 | LOC115080455[nr] |
| AMEX60DDU001040933 | LOC102354552[nr] |
| AMEX60DD017044 | DEF8 |
| AMEX60DD033506 | RAB23[nr] |
| AMEX60DD014560 | NDUFA11[nr] |
| AMEX60DD054458 | LOC104637567[nr]\|DTX2[hs] |
| AMEX60DD047415 | AMEX60DD047415 |
| AMEX60DD018196 | LOC108704594[nr] |
| AMEX60DD025772 | ATP5MF |
| AMEX60DDU001015167 | LOC107983321[nr] |
| AMEX60DD047295 | IFNAR1 |
| AMEX60DD027125 | ERVK-19[nr] |
| AMEX60DDU001008373 | AMEX60DDU001008373 |
| AMEX60DD031868 | MRPL4 |
| AMEX60DD005057 | PPFIA1 |
| AMEX60DDU001030338 | UY3_09865[nr] |
| AMEX60DDU001016386 | AMEX60DDU001016386 |
| AMEX60DD025275 | SNX15 |
| AMEX60DD024462 | AMEX60DD024462 |
| AMEX60DD007402 | LOC106542344[nr]\|ZNF3[hs] |
| AMEX60DDU001000883 | AMEX60DDU001000883 |
| AMEX60DD032685 | UBA52 |
| AMEX60DDU001003913 | AMEX60DDU001003913 |
| AMEX60DD005020 | NADSYN1 |
| AMEX60DD047490 | AMEX60DD047490 |
| AMEX60DD028499 | HMGB2.L[nr]\|HMGB2[hs] |
| AMEX60DD054805 | NSRP1 |
| AMEX60DD013679 | BSG |
| AMEX60DD008231 | GNS.L[nr]\|GNS[hs] |
| AMEX60DDU001001458 | AMEX60DDU001001458 |
| AMEX60DD019581 | CPT2 |
| AMEX60DD053750 | SIK2 |
| AMEX60DD044364 | B4GALT1[nr] |
| AMEX60DDU001014972 | AMEX60DDU001014972 |
| AMEX60DD035840 | LOC104254211[nr]\|PROKR2[hs] |
| AMEX60DDU001005036 | AMEX60DDU001005036 |
| AMEX60DD051695 | DNAJC9 |
| AMEX60DDU001021114 | GNAO1[nr] |
| AMEX60DD044823 | MFSD8 |
| AMEX60DDU001031490 | LOC112546943[nr] |
| AMEX60DD026071 | DHX30[nr] |
| AMEX60DD026215 | AMEX60DD026215 |

| | |
| --- | --- |
| AMEX60DD045301 | MONAX_5E047472[nr]\|FBXO8[hs] |
| AMEX60DD038212 | RALBP1 |
| AMEX60DDU001003006 | LOC102092385[nr]\|TMEM108[hs] |
| AMEX60DD052316 | D4764_09G0009570[nr] |
| AMEX60DD042755 | EPB41L4A |
| AMEX60DD054085 | AMEX60DD054085 |
| AMEX60DDU001002342 | AMEX60DDU001002342 |
| AMEX60DD005314 | SPI1 |
| AMEX60DDU001007992 | AMEX60DDU001007992 |
| AMEX60DDU001012448 | AMEX60DDU001012448 |
| AMEX60DDU001005535 | LOC115084588[nr] |
| AMEX60DD053266 | DR999_PMT07110[nr]\|RGS10[hs] |
| AMEX60DD034264 | LOC104083361[nr]\|MED23[hs] |
| AMEX60DD051594 | LOC115456670[nr]\|HES5[hs] |
| AMEX60DDU001001166 | PDIA3 |
| AMEX60DD043218 | TLNRD1[hs] |
| AMEX60DD010520 | LOC109918400[nr]\|ABO[hs] |
| AMEX60DD030309 | AMEX60DD030309 |
| AMEX60DD041274 | E1301_TTI023775[nr] |
| AMEX60DD009339 | SLC7A7 |
| AMEX60DD029488 | SMUG1 |
| AMEX60DDU001026872 | AMEX60DDU001026872 |
| AMEX60DD034487 | CST7[nr] |
| AMEX60DDU001033970 | LOC102361187[nr] |
| AMEX60DD002583 | N/A |
| AMEX60DDU001031203 | LOC115384260[nr] |
| AMEX60DD003659 | RFX7 |
| AMEX60DD011445 | FAM161B |
| AMEX60DD017474 | TBRG1 |
| AMEX60DD052349 | LOC115456865[nr]\|FAM131C[hs] |
| AMEX60DD019005 | COL24A1 |
| AMEX60DD013064 | AMEX60DD013064 |
| AMEX60DD007036 | AV530_013110[nr]\|NUP205[hs] |
| AMEX60DD017189 | LOC115094979[nr]\|SLC66A2[hs] |
| AMEX60DD055656 | LOC101944505[nr] |
| AMEX60DD004287 | ARNT2[nr] |
| AMEX60DD009303 | AMEX60DD009303 |
| AMEX60DD008746 | PARPI_0003782[nr]\|RPS10[hs] |
| AMEX60DD045756 | LGI2 |
| AMEX60DD004608 | AMEX60DD004608 |
| AMEX60DDU001035638 | LOC115466489[nr]\|SACS[hs] |
| AMEX60DD049678 | PRCP |
| AMEX60DD020316 | AMEX60DD020316 |
| AMEX60DDU001026149 | AMEX60DDU001026149 |
| AMEX60DD027727 | ABLIM3[nr] |

| | |
|---|---|
| AMEX60DD044390 | ECPAS |
| AMEX60DD048079 | AMEX60DD048079 |
| AMEX60DD031079 | C4H17ORF75[nr]\|C17ORF75[hs] |
| AMEX60DD025195 | LOC115098222[nr] |
| AMEX60DD042439 | TNPO1 |
| AMEX60DDU001015687 | AMEX60DDU001015687 |
| AMEX60DDU001021765 | AMEX60DDU001021765 |
| AMEX60DDU001023660 | AMEX60DDU001023660 |
| AMEX60DDU001000157 | AMEX60DDU001000157 |
| AMEX60DD048193 | UBAC2 |
| AMEX60DD049111 | FAM124A |
| AMEX60DD056068 | ZNF148 |
| AMEX60DDU001030299 | XELAEV_18000201MG[nr] |
| AMEX60DDU001017705 | AMEX60DDU001017705 |
| AMEX60DDU001041175 | AMEX60DDU001041175 |
| AMEX60DD052847 | MMS19 |
| AMEX60DDU001000226 | AMEX60DDU001000226 |
| AMEX60DD022311 | LOC106700720[nr]\|SNX13[hs] |
| AMEX60DD006259 | GPR37 |
| AMEX60DD037544 | LOC101791836[nr]\|FYTTD1[hs] |
| AMEX60DD052465 | ARID5B |
| AMEX60DDU001011876 | AMEX60DDU001011876 |
| AMEX60DDU001027140 | AMEX60DDU001027140 |
| AMEX60DD028366 | LOC102364341[nr]\|CRK[hs] |
| AMEX60DD047989 | LOC101936582[nr]\|ZNF25[hs] |
| AMEX60DD012224 | XELAEV_18005509MG[nr] |
| AMEX60DDU001025973 | AMEX60DDU001025973 |
| AMEX60DDU001027431 | AMEX60DDU001027431 |
| AMEX60DD027272 | NELFCD |
| AMEX60DDU001004848 | AMEX60DDU001004848 |
| AMEX60DDU001016110 | AMEX60DDU001016110 |
| AMEX60DD045181 | FSTL5 |
| AMEX60DDU001031818 | AMEX60DDU001031818 |
| AMEX60DDU001000314 | AMEX60DDU001000314 |
| AMEX60DD031366 | RNF213 |
| AMEX60DD041306 | ARHGEF39 |
| AMEX60DD047535 | CHD1L |
| AMEX60DD041198 | LOC107106186[nr] |
| AMEX60DD027861 | RAB24[nr] |
| AMEX60DD009067 | AMEX60DD009067 |
| AMEX60DD010463 | LOC115459511[nr]\|TRIM39[hs] |
| AMEX60DDU001009001 | LOC115097463[nr] |
| AMEX60DD051290 | VWA1 |
| AMEX60DD045332 | AGA |
| AMEX60DDU001022830 | AMEX60DDU001022830 |

| | |
| --- | --- |
| AMEX60DD030019 | EIF2AK4 |
| AMEX60DDU001012170 | LOC101516079[nr]\|ZNF84[hs] |
| AMEX60DD031354 | ENDOV |
| AMEX60DDU001013103 | AMEX60DDU001013103 |
| AMEX60DDU001017297 | AMEX60DDU001017297 |
| AMEX60DD036984 | PARPI_0007370[nr] |
| AMEX60DD045743 | SEL1L3 |
| AMEX60DD000444 | UPB1 |
| AMEX60DD005954 | ZNF706 |
| AMEX60DD029260 | CBX6 |
| AMEX60DD011504 | KNL1 |
| AMEX60DD008621 | UBE2T |
| AMEX60DD003415 | CALML4 |
| AMEX60DDU001026822 | AMEX60DDU001026822 |
| AMEX60DDU001016894 | RPL36 |
| AMEX60DDU001026111 | AMEX60DDU001026111 |
| AMEX60DDU001027286 | AMEX60DDU001027286 |
| AMEX60DD003798 | KTI12 |
| AMEX60DD016493 | UBE2S[nr] |
| AMEX60DD052008 | LRIT1 |
| AMEX60DD010935 | PPP1R18 |
| AMEX60DD009509 | LOC115556299[nr]\|KIAA1586[hs] |
| AMEX60DD050725 | BRD3OS |
| AMEX60DDU001040183 | AMEX60DDU001040183 |
| AMEX60DD046232 | AMEX60DD046232 |
| AMEX60DD050758 | AMEX60DD050758 |
| AMEX60DD026778 | RBP5[nr] |
| AMEX60DD024415 | LOC115073038[nr]\|KPTN[hs] |
| AMEX60DD010421 | AMEX60DD010421 |
| AMEX60DDU001027446 | AMEX60DDU001027446 |
| AMEX60DDU001035439 | AMEX60DDU001035439 |
| AMEX60DD047781 | LOC109302575[nr]\|STAG2[hs] |
| AMEX60DD038473 | CDKAL1 |
| AMEX60DD032204 | LOC102367929[nr]\|ZNF182[hs] |
| AMEX60DDU001017525 | AMEX60DDU001017525 |
| AMEX60DDU001003992 | AMEX60DDU001003992 |
| AMEX60DDU001003415 | AMEX60DDU001003415 |
| AMEX60DD036267 | ACBD3 |
| AMEX60DDU001033058 | AMEX60DDU001033058 |
| AMEX60DD018563 | TPR |
| AMEX60DD035612 | CEP68 |
| AMEX60DD050896 | LOC112545447[nr] |
| AMEX60DDU001031027 | AMEX60DDU001031027 |
| AMEX60DDU001008458 | IP6K3[nr] |
| AMEX60DDU001013643 | AMEX60DDU001013643 |

| | |
|---|---|
| AMEX60DD027992 | LOC115094094[nr]\|PHETA1[hs] |
| AMEX60DD035747 | LOC115189695[nr]\|PAK5[hs] |
| AMEX60DD030921 | MRPL58 |
| AMEX60DDU001038539 | AMEX60DDU001038539 |
| AMEX60DD020155 | AMEX60DD020155 |
| AMEX60DD035691 | SSTR4.L[nr]\|SSTR4[hs] |
| AMEX60DD045014 | AMEX60DD045014 |
| AMEX60DDU001030631 | AMEX60DDU001030631 |
| AMEX60DD013851 | JAK3 |
| AMEX60DDU001034676 | AMEX60DDU001034676 |
| AMEX60DDU001017799 | LOC114645493[nr] |
| AMEX60DD025428 | LAGE3 |
| AMEX60DD038776 | AMEX60DD038776 |
| AMEX60DD039005 | AMEX60DD039005 |
| AMEX60DDU001036943 | LOC112543511[nr] |
| AMEX60DD000850 | SRRD |
| AMEX60DD055531 | YBEY |
| AMEX60DD042649 | CHD1.L[nr]\|CHD1[hs] |
| AMEX60DD016045 | XELAEV_18036513MG[nr]\|FXYD7[hs] |
| AMEX60DD016819 | AMEX60DD016819 |
| AMEX60DD046313 | AMEX60DD046313 |
| AMEX60DDU001017502 | LOC112547415[nr] |
| AMEX60DDU001029870 | UY3_18610[nr] |
| AMEX60DDU001014464 | ROHU_030003[nr] |
| AMEX60DD037877 | LOC109688183[nr]\|ENOX1[hs] |
| AMEX60DDU001034373 | AMEX60DDU001034373 |
| AMEX60DD003045 | AMEX60DD003045 |
| AMEX60DDU001036752 | E1301_TTI013099[nr] |
| AMEX60DDU001021223 | LOC102461666[nr] |
| AMEX60DD052623 | CEP55 |
| AMEX60DD036776 | AMEX60DD036776 |
| AMEX60DDU001028403 | AMEX60DDU001028403 |
| AMEX60DD037919 | GLB1[nr] |
| AMEX60DD040384 | AMEX60DD040384 |
| AMEX60DDU001002317 | AMEX60DDU001002317 |
| AMEX60DD049075 | LOC104559021[nr]\|GTF2F2[hs] |
| AMEX60DD020014 | AMEX60DD020014 |
| AMEX60DDU001001891 | LOC112543511[nr] |
| AMEX60DD027800 | LOC106515066[nr] |
| AMEX60DD054274 | LOC102363742[nr]\|CASP1[hs] |
| AMEX60DDU001022699 | LOC108698892[nr] |
| AMEX60DD020167 | AMEX60DD020167 |
| AMEX60DDU001040692 | AMEX60DDU001040692 |
| AMEX60DD048391 | EIF2S3 |
| AMEX60DDU001036233 | AMEX60DDU001036233 |

| | |
| --- | --- |
| AMEX60DDU001041860 | AMEX60DDU001041860 |
| AMEX60DD040553 | ST3GAL1 |
| AMEX60DDU001015463 | AMEX60DDU001015463 |
| AMEX60DD036232 | LOC104251901[nr]\|LCLAT1[hs] |
| AMEX60DDU001015380 | AMEX60DDU001015380 |
| AMEX60DD040166 | CPQ |
| AMEX60DDU001022322 | AMEX60DDU001022322 |
| AMEX60DD034707 | RSPO3 |
| AMEX60DD029393 | LOC115094268[nr]\|ZNF22[hs] |
| AMEX60DDU001017434 | AMEX60DDU001017434 |
| AMEX60DD045512 | LOC107532884[nr]\|EXOC1[hs] |
| AMEX60DD036139 | IARS2.L[nr]\|IARS2[hs] |
| AMEX60DDU001038944 | AMEX60DDU001038944 |
| AMEX60DDU001022258 | AMEX60DDU001022258 |
| AMEX60DDU001023324 | ASPDH[nr] |
| AMEX60DD020256 | LOC103780753[nr] |
| AMEX60DD014013 | AMEX60DD014013 |
| AMEX60DDU001038995 | AMEX60DDU001038995 |
| AMEX60DD049814 | NEU3 |
| AMEX60DDU001018736 | LOC101350216[nr]\|ZNF300[hs] |
| AMEX60DD040802 | AMEX60DD040802 |
| AMEX60DDU001038093 | AMEX60DDU001038093 |
| AMEX60DD000183 | LOC115073368[nr] |
| AMEX60DD044896 | TRPC3 |
| AMEX60DDU001017043 | AMEX60DDU001017043 |
| AMEX60DD048305 | LOC114595149[nr]\|LOC100130764[hs] |
| AMEX60DDU001001707 | AMEX60DDU001001707 |
| AMEX60DDU001003426 | AMEX60DDU001003426 |
| AMEX60DDU001009046 | Z043_104285[nr]\|SCAPER[hs] |
| AMEX60DDU001004566 | AMEX60DDU001004566 |
| AMEX60DDU001032386 | AMEX60DDU001032386 |
| AMEX60DDU001017211 | AMEX60DDU001017211 |
| AMEX60DD001495 | AP2M1 |
| AMEX60DDU001006568 | AMEX60DDU001006568 |
| AMEX60DDU001035455 | ARID1B |
| AMEX60DDU001000684 | AMEX60DDU001000684 |
| AMEX60DD000994 | AP1B1 |
| AMEX60DD014701 | XELAEV_18006276MG[nr] |
| AMEX60DD006316 | TES |
| AMEX60DD031801 | LOC102569240[nr]\|CD300LF[hs] |
| AMEX60DD015024 | DENND4B |
| AMEX60DDU001012615 | AMEX60DDU001012615 |
| AMEX60DD004799 | ADM |
| AMEX60DDU001040090 | LOC102929302[nr] |
| AMEX60DD033437 | ANGPT2 |

| | |
|---|---|
| AMEX60DD026922 | LOC109927115[nr] |
| AMEX60DDU001025233 | AMEX60DDU001025233 |
| AMEX60DD022882 | BRCC3 |
| AMEX60DDU001005520 | LOC102461666[nr] |
| AMEX60DDU001005023 | AMEX60DDU001005023 |
| AMEX60DD040816 | AMEX60DD040816 |
| AMEX60DD045156 | DUI87_08938[nr]\|TMEM144[hs] |
| AMEX60DD001863 | SLC33A1 |
| AMEX60DDU001024216 | AMEX60DDU001024216 |
| AMEX60DD011860 | DHRS7 |
| AMEX60DDU001003488 | D9C73_028124[nr] |
| AMEX60DD030006 | TAMALIN |
| AMEX60DD053847 | LOC115074193[nr]\|MCAM[hs] |
| AMEX60DD052257 | RASGEF1A |
| AMEX60DD010043 | LOC115481760[nr]\|PLCL2[hs] |
| AMEX60DDU001033959 | AMEX60DDU001033959 |
| AMEX60DD023105 | AMEX60DD023105 |
| AMEX60DD012463 | LOC110203341[nr]\|ZNF300[hs] |
| AMEX60DD053922 | TAGLN |
| AMEX60DD000031 | LOC102279365[nr]\|GLT1D1[hs] |
| AMEX60DD035500 | AMEX60DD035500 |
| AMEX60DDU001016627 | AMEX60DDU001016627 |
| AMEX60DD011281 | SPTLC2 |
| AMEX60DDU001017009 | AMEX60DDU001017009 |
| AMEX60DD011645 | RTRAF |
| AMEX60DDU001041568 | AMEX60DDU001041568 |
| AMEX60DDU001023893 | LOC115108706[nr] |
| AMEX60DDU001010695 | AMEX60DDU001010695 |
| AMEX60DD045248 | SH3RF1 |
| AMEX60DD023181 | GXYLT2 |
| AMEX60DD028596 | AMEX60DD028596 |
| AMEX60DDU001012551 | AMEX60DDU001012551 |
| AMEX60DDU001024879 | AMEX60DDU001024879 |
| AMEX60DD043595 | AMEX60DD043595 |
| AMEX60DDU001004495 | AMEX60DDU001004495 |
| AMEX60DD032637 | LOC115088218[nr]\|TCF23[hs] |
| AMEX60DD044497 | SGMS2 |
| AMEX60DD000571 | DDX55 |
| AMEX60DD022442 | MEOX2 |
| AMEX60DD042223 | HTR1A |
| AMEX60DD021104 | MYH3[nr] |
| AMEX60DD017634 | ROHU_009044[nr]\|HCG42061[hs] |
| AMEX60DD040800 | HGH1 |
| AMEX60DD016943 | AMEX60DD016943 |
| AMEX60DD020366 | CCNF |

| | |
|---|---|
| AMEX60DD053787 | SORL1 |
| AMEX60DD025244 | MEN1 |
| AMEX60DDU001004819 | LLAP_16802[nr]\|USP25[hs] |
| AMEX60DD004779 | DENND5A |
| AMEX60DD004921 | ARL14EP |
| AMEX60DDU001041976 | AMEX60DDU001041976 |
| AMEX60DD033025 | AMEX60DD033025 |
| AMEX60DD025343 | LOC102359551[nr]\|FOXN2[hs] |
| AMEX60DD048456 | DMD |
| AMEX60DD017712 | LOC102352590[nr]\|GBP1[hs] |
| AMEX60DD021778 | AMEX60DD021778 |
| AMEX60DDU001011728 | AMEX60DDU001011728 |
| AMEX60DDU001029389 | LOC106733090[nr] |
| AMEX60DDU001013460 | AMEX60DDU001013460 |
| AMEX60DD028124 | HBE1[hs] |
| AMEX60DD056628 | LOC114789635[nr]\|ZNF420[hs] |
| AMEX60DD019169 | DR999_PMT11713[nr]\|BCAR3[hs] |
| AMEX60DD031316 | ACTG1 |
| AMEX60DDU001003434 | AMEX60DDU001003434 |
| AMEX60DDU001041939 | AMEX60DDU001041939 |
| AMEX60DDU001013314 | LOC109109345[nr] |
| AMEX60DD035287 | LOC112543511[nr] |
| AMEX60DDU001032663 | AMEX60DDU001032663 |
| AMEX60DD046596 | ZNF432[nr] |
| AMEX60DD036058 | PPP2R5A |
| AMEX60DDU001027747 | AMEX60DDU001027747 |
| AMEX60DD012778 | LOC115078231[nr]\|PLSCR3[hs] |
| AMEX60DDU001032458 | AMEX60DDU001032458 |
| AMEX60DD000006 | LOC115464621[nr]\|ZNF268[hs] |
| AMEX60DDU001018791 | AMEX60DDU001018791 |
| AMEX60DD029487 | AMEX60DD029487 |
| AMEX60DDU001017452 | AMEX60DDU001017452 |
| AMEX60DDU001024713 | AMEX60DDU001024713 |
| AMEX60DD031249 | LOC109684552[nr]\|SLC39A11[hs] |
| AMEX60DD013947 | AMEX60DD013947 |
| AMEX60DD011016 | AKAP5[nr] |
| AMEX60DD038262 | LOC109915287[nr]\|TRNAU1AP[hs] |
| AMEX60DD044618 | AMEX60DD044618 |
| AMEX60DD050550 | AMEX60DD050550 |
| AMEX60DD055444 | AMEX60DD055444 |
| AMEX60DD054378 | AMEX60DD054378 |
| AMEX60DD002512 | LOC109637155[nr]\|GGH[hs] |
| AMEX60DDU001002927 | AMEX60DDU001002927 |
| AMEX60DDU001011376 | LOC106702273[nr]\|ENV[hs] |
| AMEX60DD006821 | LOC107583309[nr] |

| | |
| --- | --- |
| AMEX60DDU001021499 | XELAEV_18027775MG[nr] |
| AMEX60DD044157 | KIAA1958 |
| AMEX60DDU001030273 | LOC105519961[nr]\|ZNF724[hs] |
| AMEX60DD013952 | BORCS8 |
| AMEX60DD034035 | ZBTB24 |
| AMEX60DDU001018471 | AMEX60DDU001018471 |
| AMEX60DDU001005388 | AMEX60DDU001005388 |
| AMEX60DD033788 | SYNCRIP |
| AMEX60DD013063 | LOC115078731[nr] |
| AMEX60DDU001039765 | LOC115576546[nr] |
| AMEX60DD049609 | LOC115091935[nr]\|NAALAD2[hs] |
| AMEX60DD032462 | ZNF300[nr] |
| AMEX60DD050193 | LOC103307429[nr] |
| AMEX60DD022483 | AMEX60DD022483 |
| AMEX60DD020753 | LMF1 |
| AMEX60DDU001031510 | DPX16_21124[nr]\|CNP[hs] |
| AMEX60DDU001001330 | AMEX60DDU001001330 |
| AMEX60DD002404 | PPP2R3A |
| AMEX60DDU001006515 | AMEX60DDU001006515 |
| AMEX60DD045891 | STK32B |
| AMEX60DD044336 | DR999_PMT00744[nr]\|FOCAD[hs] |
| AMEX60DD006893 | LOC104620887[nr]\|SLC6A13[hs] |
| AMEX60DDU001003739 | AMEX60DDU001003739 |
| AMEX60DD007135 | LOC115075181[nr]\|MMP17[hs] |
| AMEX60DD018390 | LOC115472760[nr]\|HCCS[hs] |
| AMEX60DD023111 | LOC115388170[nr]\|ZFP2[hs] |
| AMEX60DDU001038185 | E1301_TTI003913[nr] |
| AMEX60DDU001023847 | ROHU_010238[nr] |
| AMEX60DD032899 | AMEX60DD032899 |
| AMEX60DD028144 | LOC115658405[nr] |
| AMEX60DD025684 | WIPI2 |
| AMEX60DD044278 | DAPP1 |
| AMEX60DDU001025454 | AMEX60DDU001025454 |
| AMEX60DD002718 | AMEX60DD002718 |
| AMEX60DD016897 | CADM3 |
| AMEX60DD056633 | AMEX60DD056633 |
| AMEX60DD015847 | CETP |
| AMEX60DD016470 | AMEX60DD016470 |
| AMEX60DD017133 | MVD |
| AMEX60DDU001028230 | AMEX60DDU001028230 |
| AMEX60DD001466 | LOC106702273[nr]\|ENV[hs] |
| AMEX60DD000190 | AMEX60DD000190 |
| AMEX60DDU001020083 | AMEX60DDU001020083 |
| AMEX60DD035371 | AMEX60DD035371 |
| AMEX60DD049152 | AMEX60DD049152 |

| | |
|---|---|
| AMEX60DD012878 | POLR2A |
| AMEX60DD006296 | GPR85 |
| AMEX60DDU001040801 | AMEX60DDU001040801 |
| AMEX60DDU001022586 | NOL8[nr] |
| AMEX60DDU001016990 | IP6K3[nr] |
| AMEX60DD038184 | LOC115084509[nr]\|KRT19[hs] |
| AMEX60DDU001032391 | AMEX60DDU001032391 |
| AMEX60DD052416 | AMEX60DD052416 |
| AMEX60DDU001027541 | AMEX60DDU001027541 |
| AMEX60DD020697 | AMEX60DD020697 |
| AMEX60DDU001026648 | AMEX60DDU001026648 |
| AMEX60DD054639 | AMEX60DD054639 |
| AMEX60DDU001024484 | AMEX60DDU001024484 |
| AMEX60DD001274 | USP39 |
| AMEX60DDU001021938 | LOC106732794[nr] |
| AMEX60DD033910 | MANEA |
| AMEX60DD036731 | LOC114789697[nr]\|ZNF420[hs] |
| AMEX60DDU001027102 | AMEX60DDU001027102 |
| AMEX60DDU001036455 | AMEX60DDU001036455 |
| AMEX60DD014297 | HAUS8 |
| AMEX60DDU001005884 | LOC115086945[nr]\|PRORSD1P[hs] |
| AMEX60DDU001025921 | LOC106098505[nr] |
| AMEX60DD048301 | ABHD10 |
| AMEX60DD045964 | GPR78[nr]\|GPR26[hs] |
| AMEX60DDU001039807 | AMEX60DDU001039807 |
| AMEX60DD048702 | AMEX60DD048702 |
| AMEX60DDU001040865 | AMEX60DDU001040865 |
| AMEX60DD007443 | KMT2E |
| AMEX60DD001328 | LOC115088534[nr]\|HARBI1[hs] |
| AMEX60DD006740 | AMEX60DD006740 |
| AMEX60DDU001039137 | AMEX60DDU001039137 |
| AMEX60DD046545 | AMEX60DD046545 |
| AMEX60DDU001001277 | AMEX60DDU001001277 |
| AMEX60DD043685 | AMEX60DD043685 |
| AMEX60DD042928 | ISOC1.L[nr]\|ISOC1[hs] |
| AMEX60DD052376 | CROCC |
| AMEX60DDU001001081 | LOC115088534[nr]\|HARBI1[hs] |
| AMEX60DDU001035949 | AMEX60DDU001035949 |
| AMEX60DDU001000552 | AMEX60DDU001000552 |
| AMEX60DD046888 | DCC[nr] |
| AMEX60DD028236 | AMEX60DD028236 |
| AMEX60DD007656 | LOC115089116[nr]\|ANK1[hs] |
| AMEX60DD050178 | LOC101360075[nr]\|ZSCAN2[hs] |
| AMEX60DDU001005404 | DPX16_22896[nr] |
| AMEX60DDU001005715 | AMEX60DDU001005715 |

| | |
|---|---|
| AMEX60DD053409 | LOC100769620[nr]\|ZIK1[hs] |
| AMEX60DD007921 | NME6 |
| AMEX60DDU001015223 | AMEX60DDU001015223 |
| AMEX60DD045068 | LLAP_4646[nr]\|TRIM2[hs] |
| AMEX60DD046931 | LOC104625006[nr]\|STXBP5L[hs] |
| AMEX60DD024861 | ERCC2 |
| AMEX60DDU001013851 | LOC115777477[nr]\|ENV[hs] |
| AMEX60DDU001022144 | AFAP1L2 |
| AMEX60DD035954 | PPM1B |
| AMEX60DDU001018877 | AMEX60DDU001018877 |
| AMEX60DD013293 | LOC115078402[nr] |
| AMEX60DDU001014567 | AMEX60DDU001014567 |
| AMEX60DD027869 | DR999_PMT17275[nr]\|FAM193B[hs] |
| AMEX60DDU001006890 | AMEX60DDU001006890 |
| AMEX60DD023499 | PLXND1 |
| AMEX60DD011336 | WARS[nr]\|WARS1[hs] |
| AMEX60DD011232 | PARPI_0017170[nr]\|PTPN21[hs] |
| AMEX60DD048295 | VEGFD |
| AMEX60DDU001018325 | AMEX60DDU001018325 |
| AMEX60DDU001022563 | LOC108718530[nr] |
| AMEX60DD033010 | TP53I3[nr] |
| AMEX60DDU001002996 | LOC102461666[nr] |
| AMEX60DD016315 | AMEX60DD016315 |
| AMEX60DD036676 | AMEX60DD036676 |
| AMEX60DD040713 | LOC108791978[nr] |
| AMEX60DD053004 | TAF5 |
| AMEX60DD004521 | TNNT3.S[nr]\|TNNT3[hs] |
| AMEX60DD014629 | LOC112125120[nr]\|TRIM39[hs] |
| AMEX60DD007335 | RNF20 |
| AMEX60DDU001026360 | GSONMT00079681001[nr] |
| AMEX60DD006541 | TMEM263 |
| AMEX60DDU001006230 | AMEX60DDU001006230 |
| AMEX60DD028500 | AMEX60DD028500 |
| AMEX60DDU001023035 | PARPI_0025466[nr] |
| AMEX60DD045213 | AMEX60DD045213 |
| AMEX60DDU001016206 | AMEX60DDU001016206 |
| AMEX60DD003763 | COPS2 |
| AMEX60DD006464 | PHF21B |
| AMEX60DD005022 | TPCN2 |
| AMEX60DD051780 | HNRNPH3[nr]\|HNRNPH2[hs] |
| AMEX60DD055714 | CERS6 |
| AMEX60DD031556 | AMEX60DD031556 |
| AMEX60DDU001037537 | LOC107983103[nr] |
| AMEX60DD027459 | RNF114 |
| AMEX60DD056225 | LOC115101604[nr] |

| | |
|---|---|
| AMEX60DD046801 | PKNOX1 |
| AMEX60DDU001010411 | AMEX60DDU001010411 |
| AMEX60DD019593 | ECHDC2 |
| AMEX60DD044894 | TRPC3[nr] |
| AMEX60DDU001021671 | LOC115396492[nr] |
| AMEX60DDU001023973 | AMEX60DDU001023973 |
| AMEX60DD025008 | ZDHHC24 |
| AMEX60DD055208 | STAT1 |
| AMEX60DD026003 | AMEX60DD026003 |
| AMEX60DD005644 | LOC115418094[nr]\|ERVW-1[hs] |
| AMEX60DD042042 | WDR3[nr] |
| AMEX60DDU001029385 | GSONMT00055939001[nr] |
| AMEX60DD030421 | TLX3 |
| AMEX60DD044498 | CYP2U1[hs] |
| AMEX60DDU001012672 | AMEX60DDU001012672 |
| AMEX60DDU001009784 | AMEX60DDU001009784 |
| AMEX60DD006178 | ELOA[nr] |
| AMEX60DD046912 | AMEX60DD046912 |
| AMEX60DDU001040452 | AMEX60DDU001040452 |
| AMEX60DD000988 | NEFH |
| AMEX60DD050333 | AMEX60DD050333 |
| AMEX60DD050678 | ENTR1 |
| AMEX60DD002805 | PBDC1 |
| AMEX60DDU001037407 | AMEX60DDU001037407 |
| AMEX60DD053895 | MPZL3 |
| AMEX60DDU001024247 | AMEX60DDU001024247 |
| AMEX60DD016287 | AP2A1[nr] |
| AMEX60DDU001014032 | AMEX60DDU001014032 |
| AMEX60DD049211 | NBEA |
| AMEX60DD021983 | RAPGEF5 |
| AMEX60DDU001014051 | AMEX60DDU001014051 |
| AMEX60DD031474 | A6R68_00459[nr]\|MCRIP1[hs] |
| AMEX60DD034382 | SYNE1 |
| AMEX60DDU001023922 | AMEX60DDU001023922 |
| AMEX60DD024571 | AMEX60DD024571 |
| AMEX60DD038514 | AMEX60DD038514 |
| AMEX60DD052721 | C5H10ORF143[nr] |
| AMEX60DDU001004548 | LOC106733090[nr] |
| AMEX60DD027287 | APCDD1L |
| AMEX60DD027153 | SRXN1[nr] |
| AMEX60DDU001034421 | ORF2P[nr] |
| AMEX60DD007275 | AMEX60DD007275 |
| AMEX60DDU001011006 | LLAP_9212[nr] |
| AMEX60DDU001009137 | LOC116046581[nr] |
| AMEX60DD026278 | LOC115080455[nr]\|ZNF248[hs] |

| | |
| --- | --- |
| AMEX60DD048513 | LOC101059399[nr]\|TMSB4X[hs] |
| AMEX60DD056753 | LOC114789697[nr]\|ZNF665[hs] |
| AMEX60DDU001017030 | AMEX60DDU001017030 |
| AMEX60DD034550 | EXOC8 |
| AMEX60DDU001033309 | AMEX60DDU001033309 |
| AMEX60DD040629 | TSNARE1 |
| AMEX60DD038137 | HUS1 |
| AMEX60DD044799 | AMEX60DD044799 |
| AMEX60DD002013 | DR999_PMT16664[nr]\|TRIP12[hs] |
| AMEX60DD033847 | WDR3[nr] |
| AMEX60DD040001 | AMEX60DD040001 |
| AMEX60DD020042 | XELAEV_18029838MG[nr] |
| AMEX60DD026740 | AMEX60DD026740 |
| AMEX60DDU001029410 | AMEX60DDU001029410 |
| AMEX60DD025756 | UGT2A1[hs] |
| AMEX60DDU001020189 | AMEX60DDU001020189 |
| AMEX60DDU001025553 | AMEX60DDU001025553 |
| AMEX60DD012629 | SPAG7.L[nr]\|SPAG7[hs] |
| AMEX60DD017123 | AMEX60DD017123 |
| AMEX60DD000127 | AMEX60DD000127 |
| AMEX60DDU001030345 | AMEX60DDU001030345 |
| AMEX60DD022362 | SLC25A13.S[nr]\|SLC25A13[hs] |
| AMEX60DD009016 | LOC115073885[nr]\|PM20D1[hs] |
| AMEX60DDU001028725 | LOC114865611[nr]\|LOC105373926[hs] |
| AMEX60DD038790 | CTNND2 |
| AMEX60DD028551 | LOC106731590[nr] |
| AMEX60DD055010 | IRGC |
| AMEX60DD042337 | LOC106589173[nr]\|RPS15A[hs] |
| AMEX60DD041985 | AMEX60DD041985 |
| AMEX60DDU001003732 | AMEX60DDU001003732 |
| AMEX60DD008764 | F2P81_011071[nr]\|TAF11[hs] |
| AMEX60DD036960 | AMEX60DD036960 |
| AMEX60DD046245 | ROHU_026682[nr] |
| AMEX60DD025768 | BUD31 |
| AMEX60DD048609 | GPR180 |
| AMEX60DDU001012039 | AMEX60DDU001012039 |
| AMEX60DDU001040750 | AMEX60DDU001040750 |
| AMEX60DD029097 | AMEX60DD029097 |
| AMEX60DD040280 | LOC112977642[nr]\|OXR1[hs] |
| AMEX60DD041501 | GSTENG00003655001[nr]\|STOML2[hs] |
| AMEX60DD028064 | AMEX60DD028064 |
| AMEX60DDU001027299 | AMEX60DDU001027299 |
| AMEX60DDU001013573 | LOC112547415[nr] |
| AMEX60DD020163 | LOC108803380[nr]\|ZNF300[hs] |
| AMEX60DD026241 | FANCA |

| | |
|---|---|
| AMEX60DDU001025164 | AMEX60DDU001025164 |
| AMEX60DD006410 | ARL10B[nr]\|ARL8B[hs] |
| AMEX60DDU001015313 | AMEX60DDU001015313 |
| AMEX60DD037922 | LOC112117868[nr]\|CCR5[hs] |
| AMEX60DDU001009421 | AMEX60DDU001009421 |
| AMEX60DDU001007173 | AMEX60DDU001007173 |
| AMEX60DD018572 | AMEX60DD018572 |
| AMEX60DDU001015649 | AMEX60DDU001015649 |
| AMEX60DD039684 | RTL1[hs] |
| AMEX60DD037020 | AMEX60DD037020 |
| AMEX60DDU001020259 | AMEX60DDU001020259 |
| AMEX60DD013041 | LOC115078683[nr]\|TIPARP[hs] |
| AMEX60DDU001022507 | AMEX60DDU001022507 |
| AMEX60DD049198 | AMEX60DD049198 |
| AMEX60DDU001029821 | AMEX60DDU001029821 |
| AMEX60DD023302 | USP19 |
| AMEX60DD025335 | LOC112543511[nr] |
| AMEX60DD040277 | AMEX60DD040277 |
| AMEX60DD001616 | ZNF639 |
| AMEX60DDU001010690 | AMEX60DDU001010690 |
| AMEX60DDU001011889 | AMEX60DDU001011889 |
| AMEX60DD047951 | SYAP1 |
| AMEX60DDU001011794 | LOC115777477[nr] |
| AMEX60DDU001023656 | AMEX60DDU001023656 |
| AMEX60DD050237 | ENG |
| AMEX60DD055952 | RACK1 |
| AMEX60DD010196 | LOC107199135[nr] |
| AMEX60DD054596 | LOC107295196[nr]\|PAFAH1B1[hs] |
| AMEX60DD031042 | SCPEP1 |
| AMEX60DD044122 | N/A |
| AMEX60DDU001008240 | AMEX60DDU001008240 |
| AMEX60DDU001020353 | AMEX60DDU001020353 |
| AMEX60DD016047 | FXYD1 |
| AMEX60DDU001028131 | LOC106702273[nr]\|ENV[hs] |
| AMEX60DD004238 | AMEX60DD004238 |
| AMEX60DD043104 | PUM3 |
| AMEX60DD054111 | DUSP14 |
| AMEX60DDU001031153 | AMEX60DDU001031153 |
| AMEX60DD007612 | AMEX60DD007612 |
| AMEX60DD046491 | LOC108415789[nr]\|PRDM9[hs] |
| AMEX60DD038773 | LOC115094268[nr] |
| AMEX60DD042760 | REEP5[hs] |
| AMEX60DD038272 | LOC115082086[nr]\|ECI2[hs] |
| AMEX60DD033690 | LOC102355368[nr]\|NR0B2[hs] |
| AMEX60DD025532 | LOC115542515[nr]\|GTF2IRD2B[hs] |

| | |
| --- | --- |
| AMEX60DD026640 | LOC101952642[nr] |
| AMEX60DD047599 | LOC115092336[nr]\|MAOA[hs] |
| AMEX60DD030808 | PARPI_0013873[nr]\|RHBDF2[hs] |
| AMEX60DD045995 | SH3BP2 |
| AMEX60DDU001006382 | EIF3M |
| AMEX60DD022085 | MALSU1 |
| AMEX60DDU001034088 | BBIP1[nr] |
| AMEX60DD041155 | ZNF432[nr]\|ZNF84[hs] |
| AMEX60DD025965 | LOC114595149[nr] |
| AMEX60DD015512 | SETD6 |
| AMEX60DD018918 | AMEX60DD018918 |
| AMEX60DDU001012352 | AMEX60DDU001012352 |
| AMEX60DDU001037404 | AMEX60DDU001037404 |
| AMEX60DDU001016696 | LOC115472484[nr] |
| AMEX60DD051889 | AIFM2[nr] |
| AMEX60DDU001013180 | AMEX60DDU001013180 |
| AMEX60DDU001007912 | AMEX60DDU001007912 |
| AMEX60DDU001012368 | LOC108698892[nr]\|NYNRIN[hs] |
| AMEX60DD023396 | TPRA1 |
| AMEX60DD004066 | LOC115357087[nr]\|IDH3A[hs] |
| AMEX60DDU001040306 | AMEX60DDU001040306 |
| AMEX60DD040317 | PKHD1L1 |
| AMEX60DD016593 | LOC104512651[nr]\|N4BP1[hs] |
| AMEX60DDU001036706 | AMEX60DDU001036706 |
| AMEX60DD056113 | TSN |
| AMEX60DDU001004598 | AMEX60DDU001004598 |
| AMEX60DDU001020484 | LOC112545658[nr] |
| AMEX60DD045220 | TMEM192 |
| AMEX60DD009108 | LOC105357518[nr] |
| AMEX60DDU001010105 | AMEX60DDU001010105 |
| AMEX60DD046775 | TRAPPC10 |
| AMEX60DD020322 | CLUAP1 |
| AMEX60DD055999 | DPP10 |
| AMEX60DDU001006361 | AMEX60DDU001006361 |
| AMEX60DD051034 | AMEX60DD051034 |
| AMEX60DDU001022409 | AMEX60DDU001022409 |
| AMEX60DDU001030139 | AMEX60DDU001030139 |
| AMEX60DDU001033475 | AMEX60DDU001033475 |
| AMEX60DD010323 | LRRC3C[nr]\|LRRC3B[hs] |
| AMEX60DD019530 | LOC112120548[nr]\|TTC4[hs] |
| AMEX60DD007354 | TIMM10 |
| AMEX60DD016412 | LOC106899065[nr]\|CD163L1[hs] |
| AMEX60DDU001040913 | AMEX60DDU001040913 |
| AMEX60DD031900 | AMEX60DD031900 |
| AMEX60DDU001031531 | ROHU_036853[nr]\|NYNRIN[hs] |

| | |
|---|---|
| AMEX60DD041138 | LOC108803450[nr]\|ZNF268[hs] |
| AMEX60DDU001031082 | RTL1[nr] |
| AMEX60DDU001034210 | AMEX60DDU001034210 |
| AMEX60DDU001038715 | AMEX60DDU001038715 |
| AMEX60DDU001004522 | AMEX60DDU001004522 |
| AMEX60DDU001037424 | AMEX60DDU001037424 |
| AMEX60DDU001002782 | AMEX60DDU001002782 |
| AMEX60DD041879 | NDUFAF7 |
| AMEX60DDU001017092 | LOC112435005[nr] |
| AMEX60DDU001021915 | AMEX60DDU001021915 |
| AMEX60DD011488 | AMEX60DD011488 |
| AMEX60DDU001024122 | LOC108718530[nr]\|ERV3-2[hs] |
| AMEX60DDU001011765 | AMEX60DDU001011765 |
| AMEX60DDU001014054 | AMEX60DDU001014054 |
| AMEX60DDU001010765 | AMEX60DDU001010765 |
| AMEX60DDU001030079 | ROHU_019343[nr]\|ENV[hs] |
| AMEX60DD042152 | ANKRD55 |
| AMEX60DDU001018777 | AMEX60DDU001018777 |
| AMEX60DD001017 | DDX54 |
| AMEX60DD019929 | RPS8 |
| AMEX60DD025936 | ALKBH5 |
| AMEX60DD023815 | PTPRG |
| AMEX60DDU001037281 | LOC107375903[nr] |
| AMEX60DD047228 | DOP1B |
| AMEX60DDU001011595 | AMEX60DDU001011595 |
| AMEX60DD033797 | AMEX60DD033797 |
| AMEX60DD023081 | PRDM9 |
| AMEX60DDU001016700 | AMEX60DDU001016700 |
| AMEX60DDU001014737 | AMEX60DDU001014737 |
| AMEX60DDU001011647 | AMEX60DDU001011647 |
| AMEX60DD054542 | CCNB1IP1 |
| AMEX60DDU001025452 | AMEX60DDU001025452 |
| AMEX60DDU001022700 | DPX16_13477[nr] |
| AMEX60DD051171 | LZIC |
| AMEX60DD035681 | SSTR4.L[nr]\|SSTR4[hs] |
| AMEX60DD034871 | KATNA1 |
| AMEX60DDU001025211 | AMEX60DDU001025211 |
| AMEX60DDU001032932 | AMEX60DDU001032932 |
| AMEX60DD019202 | AMEX60DD019202 |
| AMEX60DD009066 | LRRN2 |
| AMEX60DDU001027777 | AMEX60DDU001027777 |
| AMEX60DD017214 | CRISPLD2 |
| AMEX60DD006745 | ETNK1 |
| AMEX60DD001874 | GPR149 |
| AMEX60DD056589 | AMEX60DD056589 |

| | |
| --- | --- |
| AMEX60DD004199 | NTRK3 |
| AMEX60DD011028 | BRF1 |
| AMEX60DD029859 | BAZ2A |
| AMEX60DDU001036098 | AMEX60DDU001036098 |
| AMEX60DD031038 | LOC114552212[nr] |
| AMEX60DDU001019337 | AMEX60DDU001019337 |
| AMEX60DD037025 | MTMR8 |
| AMEX60DDU001028819 | AMEX60DDU001028819 |
| AMEX60DDU001032356 | AMEX60DDU001032356 |
| AMEX60DD011308 | TC2N |
| AMEX60DDU001026026 | AMEX60DDU001026026 |
| AMEX60DDU001005638 | LOC107589444[nr]\|EEF1A1[hs] |
| AMEX60DD005293 | LOC115468841[nr] |
| AMEX60DD003902 | DR999_PMT13471[nr]\|ISLR[hs] |
| AMEX60DDU001023605 | AMEX60DDU001023605 |
| AMEX60DD031106 | SMURF2 |
| AMEX60DDU001016335 | AMEX60DDU001016335 |
| AMEX60DD007564 | LOC104371510[nr]\|GRAMD4[hs] |
| AMEX60DDU001026765 | AMEX60DDU001026765 |
| AMEX60DDU001024258 | E1301_TTI003913[nr] |
| AMEX60DD012953 | AMEX60DD012953 |
| AMEX60DDU001000849 | AMEX60DDU001000849 |
| AMEX60DDU001040165 | LOC112545207[nr] |
| AMEX60DD031289 | KIF19 |
| AMEX60DD045062 | FHDC1 |
| AMEX60DDU001025664 | LOC115134013[nr] |
| AMEX60DD003443 | AMEX60DD003443 |
| AMEX60DD012649 | MINK1[hs] |
| AMEX60DDU001028549 | LOC115090287[nr] |
| AMEX60DD005557 | LOC115100566[nr]\|RGS17[hs] |
| AMEX60DD008187 | RAP1B |
| AMEX60DD010232 | AMEX60DD010232 |
| AMEX60DD021123 | LOC115462399[nr]\|FTSJ1[hs] |
| AMEX60DDU001027112 | LOC112841841[nr] |
| AMEX60DD038179 | SACM1L |
| AMEX60DD015521 | DR999_PMT20278[nr] |
| AMEX60DD010437 | LOC115468190[nr]\|TRIM39[hs] |
| AMEX60DDU001001974 | AMEX60DDU001001974 |
| AMEX60DDU001007792 | AMEX60DDU001007792 |
| AMEX60DDU001013916 | XELAEV_18035274MG[nr]\|POL[hs] |
| AMEX60DD021479 | ATF7IP2 |
| AMEX60DDU001028561 | AMEX60DDU001028561 |
| AMEX60DD005529 | AMEX60DD005529 |
| AMEX60DD019553 | TMEM59 |
| AMEX60DD031389 | CCDC40 |

| | |
|---|---|
| AMEX60DDU001017040 | AMEX60DDU001017040 |
| AMEX60DD012120 | AVEN |
| AMEX60DD036856 | LOC115464621[nr]\|ZNF91[hs] |
| AMEX60DD025002 | VPS13A[hs] |
| AMEX60DD039699 | RB1CC1 |
| AMEX60DD000965 | ASCC2 |
| AMEX60DD012390 | AMEX60DD012390 |
| AMEX60DD002871 | ANK1 |
| AMEX60DD011270 | SLC24A4[hs] |
| AMEX60DD001359 | MYL7 |
| AMEX60DDU001036807 | AMEX60DDU001036807 |
| AMEX60DD033284 | ITGB1BP1 |
| AMEX60DD035488 | INSM1 |
| AMEX60DD031136 | HELZ |
| AMEX60DDU001012220 | AMEX60DDU001012220 |
| AMEX60DD008329 | LOC102462795[nr] |
| AMEX60DD046395 | AMEX60DD046395 |
| AMEX60DDU001026486 | AMEX60DDU001026486 |
| AMEX60DDU001031362 | AMEX60DDU001031362 |
| AMEX60DDU001018655 | AMEX60DDU001018655 |
| AMEX60DDU001014583 | LOC115355895[nr]\|LOC105373926[hs] |
| AMEX60DDU001035940 | AMEX60DDU001035940 |
| AMEX60DDU001011814 | AMEX60DDU001011814 |
| AMEX60DDU001036705 | LOC100675731[nr]\|PRDM9[hs] |
| AMEX60DD053939 | SIK3 |
| AMEX60DDU001006194 | AMEX60DDU001006194 |
| AMEX60DDU001037917 | AMEX60DDU001037917 |
| AMEX60DDU001003396 | AMEX60DDU001003396 |
| AMEX60DDU001038376 | LOC115395558[nr] |
| AMEX60DD047343 | AMEX60DD047343 |
| AMEX60DDU001037846 | AMEX60DDU001037846 |
| AMEX60DD029585 | LOC112121477[nr] |
| AMEX60DD031994 | ECSIT |
| AMEX60DD037064 | AMEX60DD037064 |
| AMEX60DD046700 | NPM1[nr] |
| AMEX60DD053575 | PRDM10 |
| AMEX60DD004512 | LOC115079190[nr]\|NT5C1A[hs] |
| AMEX60DD014529 | AMEX60DD014529 |
| AMEX60DD026062 | AMEX60DD026062 |
| AMEX60DD002569 | LSM1 |
| AMEX60DDU001038546 | AMEX60DDU001038546 |
| AMEX60DD037565 | AMEX60DD037565 |
| AMEX60DDU001005206 | LOC102461666[nr] |
| AMEX60DD016567 | LOC109289586[nr]\|NCOA5[hs] |
| AMEX60DDU001031744 | AMEX60DDU001031744 |

| | |
|---|---|
| AMEX60DD032096 | AMEX60DD032096 |
| AMEX60DD041312 | AMEX60DD041312 |
| AMEX60DD036937 | LOC113076235[nr] |
| AMEX60DDU001036443 | AMEX60DDU001036443 |
| AMEX60DD027310 | AMEX60DD027310 |
| AMEX60DDU001030670 | AMEX60DDU001030670 |
| AMEX60DDU001040364 | AMEX60DDU001040364 |
| AMEX60DD041503 | ADGRD1[nr] |
| AMEX60DD044951 | LOC108706674[nr]\|TBC1D9[hs] |
| AMEX60DD029363 | NOL12 |
| AMEX60DD009053 | TMCC2 |
| AMEX60DDU001010565 | AMEX60DDU001010565 |
| AMEX60DD038423 | LOC115085092[nr]\|RNF182[hs] |
| AMEX60DDU001019408 | AMEX60DDU001019408 |
| AMEX60DD015064 | AMEX60DD015064 |
| AMEX60DD012926 | AMEX60DD012926 |
| AMEX60DD022835 | LOC115094418[nr] |
| AMEX60DD001540 | AMEX60DD001540 |
| AMEX60DD046307 | COX18 |
| AMEX60DDU001041574 | AMEX60DDU001041574 |
| AMEX60DDU001002956 | AMEX60DDU001002956 |
| AMEX60DD051486 | DDI2 |
| AMEX60DDU001003654 | AMEX60DDU001003654 |
| AMEX60DD018946 | IFI44L |
| AMEX60DDU001012732 | LOC115460730[nr] |
| AMEX60DD016448 | LOC115080852[nr]\|ZNF594[hs] |
| AMEX60DD046477 | AMEX60DD046477 |
| AMEX60DDU001003485 | AMEX60DDU001003485 |
| AMEX60DDU001037039 | AMEX60DDU001037039 |
| AMEX60DDU001023946 | AMEX60DDU001023946 |
| AMEX60DD039703 | LOC116223618[nr] |
| AMEX60DD001847 | PHYPO_G00211450[nr]\|CCNL1[hs] |
| AMEX60DD051545 | CAPZB |
| AMEX60DD056366 | ANKZF1 |
| AMEX60DD031977 | GADD45GIP1 |
| AMEX60DDU001028603 | LOC114645493[nr]\|FLJ45337[hs] |
| AMEX60DD014843 | FAM189B |
| AMEX60DDU001003205 | LOC106594820[nr]\|XPO1[hs] |
| AMEX60DD034066 | SCML4 |
| AMEX60DD041371 | LOC115083627[nr]\|ZNF84[hs] |
| AMEX60DDU001038525 | AMEX60DDU001038525 |
| AMEX60DD047763 | LOC104839887[nr]\|HERC2[hs] |
| AMEX60DD011802 | PIGH |
| AMEX60DD009299 | LTB4R2[nr]\|LTB4R[hs] |
| AMEX60DD003196 | AMEX60DD003196 |

| | |
|---|---|
| AMEX60DDU001036675 | AMEX60DDU001036675 |
| AMEX60DDU001010274 | HS2ST1 |
| AMEX60DDU001031659 | AMEX60DDU001031659 |
| AMEX60DD017071 | SULT2B1[nr] |
| AMEX60DD047858 | RFX8 |
| AMEX60DDU001013639 | AMEX60DDU001013639 |
| AMEX60DD025715 | ACTG1[nr]\|ACTB[hs] |
| AMEX60DDU001024237 | PARPI_0009195[nr] |
| AMEX60DDU001029108 | AMEX60DDU001029108 |
| AMEX60DDU001022338 | AMEX60DDU001022338 |
| AMEX60DD015822 | LOC115088024[nr]\|ZNF157[hs] |
| AMEX60DDU001025093 | AMEX60DDU001025093 |
| AMEX60DDU001024528 | AMEX60DDU001024528 |
| AMEX60DD003593 | HDC |
| AMEX60DDU001021879 | AMEX60DDU001021879 |
| AMEX60DD050253 | LOC109061498[nr]\|FPGS[hs] |
| AMEX60DDU001023339 | LOC102461666[nr] |
| AMEX60DDU001004888 | AMEX60DDU001004888 |
| AMEX60DD031842 | COL5A3 |
| AMEX60DDU001000791 | LOC115084588[nr] |
| AMEX60DD047955 | TXLNG |
| AMEX60DD051666 | SPOCK2 |
| AMEX60DD001197 | AMEX60DD001197 |
| AMEX60DDU001041746 | AMEX60DDU001041746 |
| AMEX60DD040502 | CYRIB |
| AMEX60DDU001020659 | AMEX60DDU001020659 |
| AMEX60DD043248 | GKAP1 |
| AMEX60DD025431 | FAM3A |
| AMEX60DD008058 | LOC115099208[nr] |
| AMEX60DD023138 | SMIM4 |
| AMEX60DDU001029168 | AMEX60DDU001029168 |
| AMEX60DD039538 | LOC103092306[nr] |
| AMEX60DD019580 | LOC113406550[nr]\|CPT2[hs] |
| AMEX60DDU001001203 | AMEX60DDU001001203 |
| AMEX60DD044089 | G3BP2 |
| AMEX60DDU001008790 | AMEX60DDU001008790 |
| AMEX60DD016788 | PMF1 |
| AMEX60DD004118 | FBXO22 |
| AMEX60DDU001041891 | LOC112544000[nr] |
| AMEX60DDU001041186 | LOC115461536[nr] |
| AMEX60DDU001038065 | AMEX60DDU001038065 |
| AMEX60DDU001041091 | AMEX60DDU001041091 |
| AMEX60DD026267 | HB-AM[nr]\|GLNC1[hs] |
| AMEX60DDU001001334 | AMEX60DDU001001334 |
| AMEX60DD036279 | SRP9 |

| | |
|---|---|
| AMEX60DDU001035999 | RPS2 |
| AMEX60DDU001037718 | AMEX60DDU001037718 |
| AMEX60DD051911 | PCBD1 |
| AMEX60DDU001032369 | LOC112432775[nr] |
| AMEX60DD025962 | LOC115572840[nr] |
| AMEX60DD011846 | AMEX60DD011846 |
| AMEX60DD024860 | KLC3 |
| AMEX60DD048465 | ACOT9 |
| AMEX60DDU001030035 | AMEX60DDU001030035 |
| AMEX60DD006147 | AMEX60DD006147 |
| AMEX60DDU001000895 | AMEX60DDU001000895 |
| AMEX60DD010645 | LOC112547415[nr] |
| AMEX60DDU001038892 | LOC104916998[nr] |
| AMEX60DD033901 | CCP110 |
| AMEX60DDU001023727 | LOC112844208[nr] |
| AMEX60DDU001032147 | AMEX60DDU001032147 |
| AMEX60DD019417 | LOC106702273[nr] |
| AMEX60DD003872 | HEXA[nr] |
| AMEX60DDU001015958 | AMEX60DDU001015958 |
| AMEX60DD000029 | PARPI_0010196[nr] |
| AMEX60DDU001032745 | LOC102461666[nr] |
| AMEX60DDU001007808 | ROHU_019343[nr] |
| AMEX60DD011738 | AMEX60DD011738 |
| AMEX60DD017288 | LENG8 |
| AMEX60DD044786 | AMEX60DD044786 |
| AMEX60DDU001026445 | AMEX60DDU001026445 |
| AMEX60DD025710 | AMEX60DD025710 |
| AMEX60DD035670 | AMEX60DD035670 |
| AMEX60DD054881 | AMEX60DD054881 |
| AMEX60DDU001033570 | AMEX60DDU001033570 |
| AMEX60DD030803 | RHBDF2 |
| AMEX60DD053934 | AMEX60DD053934 |
| AMEX60DD032272 | LOC113432645[nr]\|ZNF79[hs] |
| AMEX60DD038786 | ROPN1L |
| AMEX60DD010850 | AMEX60DD010850 |
| AMEX60DD039466 | COLEC12 |
| AMEX60DD043719 | AMEX60DD043719 |
| AMEX60DD026803 | LOC115457718[nr]\|TPRG1L[hs] |
| AMEX60DDU001034983 | LOC112545658[nr] |
| AMEX60DDU001029144 | AMEX60DDU001029144 |
| AMEX60DD024600 | SERTAD1[nr]\|SERTAD2[hs] |
| AMEX60DD050503 | AMEX60DD050503 |
| AMEX60DD039859 | ARFGEF1 |
| AMEX60DDU001041609 | AMEX60DDU001041609 |
| AMEX60DD004778 | LOC104464692[nr]\|DENND5A[hs] |

| | |
| --- | --- |
| AMEX60DDU001040566 | AMEX60DDU001040566 |
| AMEX60DD054315 | LOC111947684[nr] |
| AMEX60DDU001018198 | AMEX60DDU001018198 |
| AMEX60DD006149 | AMEX60DD006149 |
| AMEX60DD033605 | EEF1A1 |
| AMEX60DDU001009903 | AMEX60DDU001009903 |
| AMEX60DD007397 | LOC115094349[nr]\|ZNF793[hs] |
| AMEX60DDU001029077 | D9C73_028124[nr] |
| AMEX60DD037119 | CR1-3[nr] |
| AMEX60DD046526 | LOC102837583[nr]\|ZNF300[hs] |
| AMEX60DD053872 | BCL9L |
| AMEX60DD036784 | LOC104539825[nr]\|TAF1[hs] |
| AMEX60DD042292 | AMEX60DD042292 |
| AMEX60DDU001035807 | AMEX60DDU001035807 |
| AMEX60DD021294 | LOC104079251[nr]\|GARS1[hs] |
| AMEX60DD055492 | ARL4C |
| AMEX60DD052543 | PRKG1 |
| AMEX60DD029705 | ATP5F1B |
| AMEX60DD003280 | E1301_TTI013882[nr] |
| AMEX60DDU001024159 | AMEX60DDU001024159 |
| AMEX60DD011607 | LRFN5 |
| AMEX60DDU001021922 | LOC109112382[nr] |
| AMEX60DD020992 | TIMP1 |
| AMEX60DD029998 | LOC115087389[nr]\|PRPF40A[hs] |
| AMEX60DD018465 | LOC112543511[nr] |
| AMEX60DD043537 | NOA1 |
| AMEX60DD034542 | NUP133 |
| AMEX60DD056058 | LMLN |
| AMEX60DD012099 | PCNX1[nr] |
| AMEX60DDU001017864 | AMEX60DDU001017864 |
| AMEX60DDU001012162 | LOC102461666[nr] |
| AMEX60DDU001004554 | AMEX60DDU001004554 |
| AMEX60DD047598 | LOC115469568[nr] |
| AMEX60DD047577 | LOC116043362[nr]\|LC27[hs] |
| AMEX60DD047016 | LOC103770045[nr]\|B3GAT1[hs] |
| AMEX60DD031945 | LOC115082343[nr]\|RAB3D[hs] |
| AMEX60DD002785 | LGI3 |
| AMEX60DD050599 | TTLL11 |
| AMEX60DDU001011685 | NAP1L1.S[nr] |
| AMEX60DDU001025552 | AMEX60DDU001025552 |
| AMEX60DDU001010655 | AMEX60DDU001010655 |
| AMEX60DD000676 | MYL2 |
| AMEX60DDU001036278 | AMEX60DDU001036278 |
| AMEX60DDU001008197 | LOC108264069[nr]\|LOC105373926[hs] |
| AMEX60DDU001005515 | AMEX60DDU001005515 |

| | |
|---|---|
| AMEX60DD006943 | AMEX60DD006943 |
| AMEX60DDU001040018 | AMEX60DDU001040018 |
| AMEX60DD051160 | AMEX60DD051160 |
| AMEX60DDU001007201 | AMEX60DDU001007201 |
| AMEX60DDU001040035 | AMEX60DDU001040035 |
| AMEX60DD025419 | RPB7[nr]\|POLR2G[hs] |
| AMEX60DDU001023268 | LOC106565892[nr] |
| AMEX60DD007666 | TMTC2 |
| AMEX60DD021144 | CYP3A43/CYP3A4[hs] |
| AMEX60DD019280 | LOC113407383[nr] |
| AMEX60DD029819 | LOC115087628[nr]\|KRT76[hs] |
| AMEX60DDU001027382 | AMEX60DDU001027382 |
| AMEX60DD001561 | LOC115082526[nr]\|SLC7A14[hs] |
| AMEX60DD052040 | TRIM62 |
| AMEX60DDU001013119 | XELAEV_18041766MG[nr] |
| AMEX60DDU001002933 | PRDM8 |
| AMEX60DDU001005566 | AMEX60DDU001005566 |
| AMEX60DD046280 | EXOC6B |
| AMEX60DD016261 | PRMT1 |
| AMEX60DD027213 | NOL4L |
| AMEX60DDU001013840 | LOC111559200[nr] |
| AMEX60DDU001011707 | AMEX60DDU001011707 |
| AMEX60DDU001018481 | LOC105357518[nr] |
| AMEX60DD042092 | ESM1 |
| AMEX60DD008236 | D9C73_028124[nr] |
| AMEX60DD048408 | AMEX60DD048408 |
| AMEX60DDU001018802 | LOC102461666[nr] |
| AMEX60DD029886 | LOC115465890[nr]\|TMEM198[hs] |
| AMEX60DDU001019193 | LOC102461666[nr] |
| AMEX60DD034601 | DR999_PMT08527[nr]\|LYST[hs] |
| AMEX60DD055856 | AMEX60DD055856 |
| AMEX60DD040763 | LOC115481258[nr]\|EPPK1[hs] |
| AMEX60DDU001009084 | AMEX60DDU001009084 |
| AMEX60DD045265 | AADAT |
| AMEX60DDU001021883 | AMEX60DDU001021883 |
| AMEX60DD000484 | RNF185 |
| AMEX60DDU001037431 | LOC108703992[nr] |
| AMEX60DDU001013497 | AMEX60DDU001013497 |
| AMEX60DDU001007764 | AMEX60DDU001007764 |
| AMEX60DD015031 | LOC112547415[nr] |
| AMEX60DD001091 | RFC5 |
| AMEX60DD053860 | LOC107386469[nr]\|H2AC21[hs] |
| AMEX60DD055990 | LOC114595149[nr] |
| AMEX60DD001478 | AMEX60DD001478 |
| AMEX60DDU001040401 | AMEX60DDU001040401 |

| | |
|---|---|
| AMEX60DD016701 | LOC110082030[nr]\|ZNF536[hs] |
| AMEX60DD048663 | FARP1 |
| AMEX60DD005855 | AMEX60DD005855 |
| AMEX60DD055544 | COL18A1[nr] |
| AMEX60DD001811 | IFT80 |
| AMEX60DD040016 | CADR_000027249[nr]\|RALYL[hs] |
| AMEX60DDU001037855 | AMEX60DDU001037855 |
| AMEX60DD023593 | CRBN |
| AMEX60DDU001040249 | AMEX60DDU001040249 |
| AMEX60DD020173 | LOC103281476[nr]\|ZNF79[hs] |
| AMEX60DDU001020103 | STK17A |
| AMEX60DD020786 | FAHD1[nr] |
| AMEX60DD022595 | FLJ25863 |
| AMEX60DDU001025365 | AMEX60DDU001025365 |
| AMEX60DDU001021396 | LOC106702273[nr]\|ENV[hs] |
| AMEX60DD013619 | R3HDM4 |
| AMEX60DDU001003112 | LOC106732794[nr] |
| AMEX60DD000141 | SEPT5IN.S[nr]\|SEPTIN5[hs] |
| AMEX60DD041575 | AMEX60DD041575 |
| AMEX60DDU001000509 | HMGXB3 |
| AMEX60DDU001012169 | AMEX60DDU001012169 |
| AMEX60DDU001025739 | AMEX60DDU001025739 |
| AMEX60DD030490 | ST13 |
| AMEX60DDU001018328 | LOC112842973[nr] |
| AMEX60DDU001038776 | AMEX60DDU001038776 |
| AMEX60DDU001012980 | AMEX60DDU001012980 |
| AMEX60DD018858 | DNASE2B |
| AMEX60DD005793 | E1301_TTI017617[nr]\|LOC105373926[hs] |
| AMEX60DDU001004470 | AMEX60DDU001004470 |
| AMEX60DDU001020675 | AMEX60DDU001020675 |
| AMEX60DD046389 | LOC112108187[nr]\|TRIM27[hs] |
| AMEX60DD016386 | ALDH16A1[hs] |
| AMEX60DD045880 | DR999_PMT11385[nr]\|ZBTB49[hs] |
| AMEX60DDU001018932 | AMEX60DDU001018932 |
| AMEX60DD016706 | AMEX60DD016706 |
| AMEX60DD019844 | AMEX60DD019844 |
| AMEX60DD025999 | AMEX60DD025999 |
| AMEX60DD051674 | DNAJB12 |
| AMEX60DD056680 | DPX16_23792[nr] |
| AMEX60DD003715 | AMEX60DD003715 |
| AMEX60DD028046 | THOC6 |
| AMEX60DDU001006019 | AMEX60DDU001006019 |
| AMEX60DD011290 | ADCK1 |
| AMEX60DD044153 | PTBP3 |
| AMEX60DD012001 | CRIP2 |

| | |
| --- | --- |
| AMEX60DD000813 | LOC114552212[nr] |
| AMEX60DD013588 | AMEX60DD013588 |
| AMEX60DDU001009205 | AMEX60DDU001009205 |
| AMEX60DDU001013589 | AMEX60DDU001013589 |
| AMEX60DD024924 | LOC105601907[nr]\|ZNF91[hs] |
| AMEX60DDU001030508 | AMEX60DDU001030508 |
| AMEX60DD048999 | SPRYD7 |
| AMEX60DDU001032957 | CIB84_007447[nr]\|CSMD1[hs] |
| AMEX60DDU001017608 | LOC111947684[nr] |
| AMEX60DD022604 | AMEX60DD022604 |
| AMEX60DDU001026236 | AMEX60DDU001026236 |
| AMEX60DDU001022851 | AMEX60DDU001022851 |
| AMEX60DDU001032698 | AMEX60DDU001032698 |
| AMEX60DD008975 | AMEX60DD008975 |
| AMEX60DDU001017788 | LOC112842401[nr]\|ENV[hs] |
| AMEX60DD042148 | AMEX60DD042148 |
| AMEX60DD012586 | SPEN[nr] |
| AMEX60DD014658 | POLE4 |
| AMEX60DDU001017336 | AMEX60DDU001017336 |
| AMEX60DDU001040812 | PRDM9 |
| AMEX60DDU001024722 | ROHU_016906[nr] |
| AMEX60DD020273 | AMEX60DD020273 |
| AMEX60DD000163 | TANGO2 |
| AMEX60DD038603 | LOC111650550[nr]\|RPS8[hs] |
| AMEX60DDU001031435 | AMEX60DDU001031435 |
| AMEX60DD005534 | AMEX60DD005534 |
| AMEX60DD001565 | AMEX60DD001565 |
| AMEX60DD025571 | IDH3G[hs] |
| AMEX60DD003567 | LOC108804804[nr]\|LMNA[hs] |
| AMEX60DDU001007829 | AMEX60DDU001007829 |
| AMEX60DD024704 | PARPI_0034269[nr]\|POLR2I[hs] |
| AMEX60DDU001040235 | LOC116219103[nr] |
| AMEX60DD045251 | LOC104080960[nr]\|NEK1[hs] |
| AMEX60DD009958 | FAM117A |
| AMEX60DDU001037858 | LOC102361187[nr] |
| AMEX60DD024207 | MON1A |
| AMEX60DD002523 | PRLHR |
| AMEX60DDU001035074 | AMEX60DDU001035074 |
| AMEX60DD027951 | ARMC5 |
| AMEX60DD049451 | CWF19L2 |
| AMEX60DD029461 | AMEX60DD029461 |
| AMEX60DD050318 | NUP188 |
| AMEX60DD045943 | LOC112547415[nr] |
| AMEX60DD017008 | AMEX60DD017008 |
| AMEX60DD001421 | RASSF2 |

| | |
|---|---|
| AMEX60DD001724 | ATP13A3 |
| AMEX60DD038400 | LOC115085004[nr]\|SERPINB6[hs] |
| AMEX60DD045143 | GLRB |
| AMEX60DDU001006012 | LOC102461666[nr] |
| AMEX60DD010883 | MR1[hs] |
| AMEX60DD000489 | ACADS |
| AMEX60DDU001001673 | AMEX60DDU001001673 |
| AMEX60DD034925 | AMEX60DD034925 |
| AMEX60DD025388 | LOC112842973[nr] |
| AMEX60DD002285 | PIGX |
| AMEX60DD025151 | PELI3 |
| AMEX60DD001464 | AMEX60DD001464 |
| AMEX60DDU001030864 | AMEX60DDU001030864 |
| AMEX60DDU001025732 | POL[nr] |
| AMEX60DDU001012438 | AMEX60DDU001012438 |
| AMEX60DD043645 | LOC112060683[nr]\|ZNF485[hs] |
| AMEX60DDU001032157 | PARPI_0023914[nr] |
| AMEX60DD022694 | AMEX60DD022694 |
| AMEX60DDU001024213 | AMEX60DDU001024213 |
| AMEX60DD040427 | CRCP |
| AMEX60DD019586 | AMEX60DD019586 |
| AMEX60DDU001035255 | AMEX60DDU001035255 |
| AMEX60DD035381 | CD82[nr] |
| AMEX60DDU001023279 | AMEX60DDU001023279 |
| AMEX60DDU001004659 | AMEX60DDU001004659 |
| AMEX60DD040361 | EIF3H |
| AMEX60DD048208 | TPP2 |
| AMEX60DD007629 | LBR |
| AMEX60DDU001002975 | AMEX60DDU001002975 |
| AMEX60DDU001007516 | AMEX60DDU001007516 |
| AMEX60DD050425 | NTNG2.L[nr]\|NTNG2[hs] |
| AMEX60DDU001020641 | AMEX60DDU001020641 |
| AMEX60DD033279 | ADAM17 |
| AMEX60DD035928 | PIGF |
| AMEX60DD044956 | LOC102361187[nr]\|ZBED8[hs] |
| AMEX60DDU001007296 | AMEX60DDU001007296 |
| AMEX60DD011223 | SPC25 |
| AMEX60DDU001024489 | AMEX60DDU001024489 |
| AMEX60DD002944 | AMEX60DD002944 |
| AMEX60DD028491 | N/A |
| AMEX60DD017783 | AMEX60DD017783 |
| AMEX60DD018857 | RPF1 |
| AMEX60DDU001026638 | AMEX60DDU001026638 |
| AMEX60DD029555 | AMEX60DD029555 |
| AMEX60DD049023 | ITM2B |

| | |
| --- | --- |
| AMEX60DD046251 | AMEX60DD046251 |
| AMEX60DD022977 | AMEX60DD022977 |
| AMEX60DD004720 | C4H11ORF58[nr]\|C11ORF58[hs] |
| AMEX60DDU001039254 | AMEX60DDU001039254 |
| AMEX60DD034388 | AIG1 |
| AMEX60DD022091 | TOMM7 |
| AMEX60DDU001010382 | AB205_0017970[nr] |
| AMEX60DD052786 | SLC25A28 |
| AMEX60DD019613 | CC2D1B[nr] |
| AMEX60DD035063 | GINS1 |
| AMEX60DDU001005201 | ROHU_019343[nr]\|ENV[hs] |
| AMEX60DD018724 | NEK7 |
| AMEX60DD028894 | AMEX60DD028894 |
| AMEX60DDU001014673 | TMEM132E |
| AMEX60DDU001038209 | LOC115468312[nr]\|TRIM39[hs] |
| AMEX60DDU001033431 | AMEX60DDU001033431 |
| AMEX60DD010427 | LOC115085687[nr]\|TRIM39[hs] |
| AMEX60DDU001039193 | AMEX60DDU001039193 |
| AMEX60DDU001027223 | LOC109070705[nr] |
| AMEX60DDU001027641 | AMEX60DDU001027641 |
| AMEX60DDU001035174 | AMEX60DDU001035174 |
| AMEX60DD052319 | AMEX60DD052319 |
| AMEX60DD025551 | ATP2B3 |
| AMEX60DDU001007352 | AMEX60DDU001007352 |
| AMEX60DDU001034540 | AMEX60DDU001034540 |
| AMEX60DD048271 | TMCO3 |
| AMEX60DD038047 | SEPTIN7 |
| AMEX60DDU001011656 | LOC568735[nr] |
| AMEX60DD045557 | DR999_PMT01613[nr]\|SCFD2[hs] |
| AMEX60DDU001039820 | AMEX60DDU001039820 |
| AMEX60DD037151 | SLTM[nr] |
| AMEX60DDU001018104 | HES1 |
| AMEX60DDU001022078 | AMEX60DDU001022078 |
| AMEX60DD003837 | SNX1 |
| AMEX60DDU001040515 | AMEX60DDU001040515 |
| AMEX60DD030883 | AMEX60DD030883 |
| AMEX60DD008234 | TBK1 |
| AMEX60DD022332 | COL28A1 |
| AMEX60DD006034 | COL16A1 |
| AMEX60DD028449 | AMEX60DD028449 |
| AMEX60DD035206 | DV515_00010557[nr] |
| AMEX60DD039042 | TMEFF1 |
| AMEX60DD035291 | PARPI_0027523[nr] |
| AMEX60DD027055 | LOC104464668[nr]\|PRPF6[hs] |
| AMEX60DD032640 | LOC115088215[nr] |

| | |
|---|---|
| AMEX60DD047003 | PARPI_0001527[nr]\|LSAMP[hs] |
| AMEX60DD051457 | ACOT7[hs] |
| AMEX60DD012724 | EPHB4 |
| AMEX60DD039312 | RTTN |
| AMEX60DDU001042071 | LOC102452793[nr] |
| AMEX60DDU001028695 | LOC115077192[nr] |
| AMEX60DD011792 | LOC116280854[nr] |
| AMEX60DD011793 | LOC116280854[nr] |
| AMEX60DDU001005712 | PARPI_0016641[nr] |
| AMEX60DDU001029495 | POL[nr] |
| AMEX60DD002043 | AMEX60DD002043 |
| AMEX60DD030805 | AMEX60DD030805 |
| AMEX60DD025272 | BATF2 |
| AMEX60DDU001012535 | AMEX60DDU001012535 |
| AMEX60DD023019 | AMEX60DD023019 |
| AMEX60DDU001032757 | AMEX60DDU001032757 |
| AMEX60DDU001037607 | AMEX60DDU001037607 |
| AMEX60DDU001012060 | AMEX60DDU001012060 |
| AMEX60DD053472 | UBASH3B |
| AMEX60DD043641 | LOC115094265[nr]\|ZNF454[hs] |
| AMEX60DD014824 | ASH1L |
| AMEX60DDU001009376 | D4764_22G0000730[nr] |
| AMEX60DD022333 | AMEX60DD022333 |
| AMEX60DDU001015160 | AMEX60DDU001015160 |
| AMEX60DD011117 | DR999_PMT11957[nr]\|ACTR10[hs] |
| AMEX60DD023519 | VHL[nr] |
| AMEX60DD024289 | AMEX60DD024289 |
| AMEX60DD055360 | AMEX60DD055360 |
| AMEX60DDU001030768 | AMEX60DDU001030768 |
| AMEX60DD008292 | LOC104558934[nr]\|SCAF11[hs] |
| AMEX60DD049106 | VWA8 |
| AMEX60DD036806 | NONO |
| AMEX60DDU001015581 | LOC109085450[nr] |
| AMEX60DD035047 | GTF3C1 |
| AMEX60DD010998 | LOC101027287[nr]\|SGPP1[hs] |
| AMEX60DD010527 | AMEX60DD010527 |
| AMEX60DD020903 | EOD39_1642[nr] |
| AMEX60DDU001033479 | AMEX60DDU001033479 |
| AMEX60DD056718 | LOC102929739[nr]\|ZNF34[hs] |
| AMEX60DD019259 | LRRIQ3 |
| AMEX60DD040167 | MTDH |
| AMEX60DDU001035215 | LOC101166204[nr] |
| AMEX60DD035356 | LOC101838869[nr]\|COX20[hs] |
| AMEX60DD046246 | SPEF1 |
| AMEX60DD010001 | ARL4D |

| | |
|---|---|
| AMEX60DDU001005794 | DDRGK1[nr] |
| AMEX60DDU001026740 | AMEX60DDU001026740 |
| AMEX60DD003489 | LOC115088534[nr]\|HARBI1[hs] |
| AMEX60DD050842 | LOC102940373[nr]\|EDEM3[hs] |
| AMEX60DD028340 | LOC113746826[nr]\|ASPHD2[hs] |
| AMEX60DD010950 | LOC112545447[nr] |
| AMEX60DD047904 | AMEX60DD047904 |
| AMEX60DD010912 | PSMB8 |
| AMEX60DD026295 | LOC107297395[nr]\|VMO1[hs] |
| AMEX60DD022837 | LOC115082059[nr]\|GLOD5[hs] |
| AMEX60DDU001009770 | AMEX60DDU001009770 |
| AMEX60DDU001011047 | AMEX60DDU001011047 |
| AMEX60DDU001013912 | AMEX60DDU001013912 |
| AMEX60DD049077 | AMEX60DD049077 |
| AMEX60DDU001029561 | N6AMT1[nr] |
| AMEX60DD023160 | DUSP7[nr] |
| AMEX60DDU001029040 | LOC102462795[nr] |
| AMEX60DDU001040253 | LOC108698892[nr]\|ERV3-2[hs] |
| AMEX60DD047842 | PDCL3 |
| AMEX60DD048140 | AMEX60DD048140 |
| AMEX60DD050244 | AMEX60DD050244 |
| AMEX60DDU001021834 | AMEX60DDU001021834 |
| AMEX60DDU001033597 | FTH1[hs] |
| AMEX60DDU001018146 | LOC115370421[nr] |
| AMEX60DD047855 | RNF149 |
| AMEX60DD011062 | LOC115477099[nr] |
| AMEX60DDU001039686 | AMEX60DDU001039686 |
| AMEX60DD020663 | AMEX60DD020663 |
| AMEX60DD019773 | FAAH.1[nr]\|FAAH[hs] |
| AMEX60DD032409 | LOC115478329[nr] |
| AMEX60DD034253 | STX7 |
| AMEX60DDU001024995 | LOC114463411[nr] |
| AMEX60DDU001023837 | LOC112543511[nr] |
| AMEX60DD007046 | AMEX60DD007046 |
| AMEX60DD051753 | SORBS1 |
| AMEX60DD043583 | LEPROTL1 |
| AMEX60DD039672 | PPDPFL[nr] |
| AMEX60DD040117 | RAD54B |
| AMEX60DD000902 | LOC112104526[nr]\|SLC2A9[hs] |
| AMEX60DDU001005481 | AMEX60DDU001005481 |
| AMEX60DD041845 | AMEX60DD041845 |
| AMEX60DDU001014979 | LOC112543511[nr] |
| AMEX60DD039083 | KCNG2[nr]\|KCNG1[hs] |
| AMEX60DDU001031124 | AMEX60DDU001031124 |
| AMEX60DDU001001372 | AMEX60DDU001001372 |

| | |
|---|---|
| AMEX60DD052946 | AMEX60DD052946 |
| AMEX60DDU001002280 | LOC116037199[nr] |
| AMEX60DD054019 | AMEX60DD054019 |
| AMEX60DDU001008222 | LOC112432775[nr] |
| AMEX60DDU001017201 | AMEX60DDU001017201 |
| AMEX60DD038213 | TWSG1 |
| AMEX60DD045863 | ZNF518B[nr] |
| AMEX60DD010180 | AMEX60DD010180 |
| AMEX60DD012393 | AMEX60DD012393 |
| AMEX60DD021947 | HOXA3 |
| AMEX60DDU001025141 | AMEX60DDU001025141 |
| AMEX60DDU001007800 | AMEX60DDU001007800 |
| AMEX60DD024900 | D9C73_027807[nr]\|QPCTL[hs] |
| AMEX60DD052494 | UBE2D1[nr] |
| AMEX60DD005929 | AMEX60DD005929 |
| AMEX60DD051113 | LOC106856377[nr]\|FBXO2[hs] |
| AMEX60DDU001011137 | RAD51D[nr] |
| AMEX60DD021888 | ARHGAP21 |
| AMEX60DDU001000782 | AMEX60DDU001000782 |
| AMEX60DDU001032002 | BAYA_7475[nr]\|PKM[hs] |
| AMEX60DD045958 | LOC104157909[nr]\|AFAP1[hs] |
| AMEX60DDU001023829 | AMEX60DDU001023829 |
| AMEX60DD042743 | AMEX60DD042743 |
| AMEX60DDU001000176 | AMEX60DDU001000176 |
| AMEX60DDU001034842 | XELAEV_18035275MG[nr] |
| AMEX60DDU001023278 | AMEX60DDU001023278 |
| AMEX60DD003586 | PDE8A[hs] |
| AMEX60DD020418 | AMEX60DD020418 |
| AMEX60DD003452 | LOC108711469[nr]\|SV2B[hs] |
| AMEX60DDU001017661 | AMEX60DDU001017661 |
| AMEX60DDU001026835 | LOC115460730[nr]\|NAG13[hs] |
| AMEX60DDU001004048 | AMEX60DDU001004048 |
| AMEX60DDU001026515 | LOC115139094[nr] |
| AMEX60DD054812 | ANKRD13B |
| AMEX60DD054059 | DV515_00012778[nr]\|DERL2[hs] |
| AMEX60DDU001039925 | LOC113405350[nr] |
| AMEX60DDU001016307 | LOC112543511[nr] |
| AMEX60DD056262 | LOC115459295[nr]\|TMBIM1[hs] |
| AMEX60DDU001018826 | AMEX60DDU001018826 |
| AMEX60DDU001012250 | LOC115825445[nr] |
| AMEX60DDU001021951 | AMEX60DDU001021951 |
| AMEX60DD034594 | AMEX60DD034594 |
| AMEX60DD018093 | AMEX60DD018093 |
| AMEX60DDU001030226 | AMEX60DDU001030226 |
| AMEX60DD054110 | TADA2A |

| | |
| --- | --- |
| AMEX60DD001185 | AIFM3[hs] |
| AMEX60DDU001012075 | ORF2P[nr] |
| AMEX60DD032329 | AMEX60DD032329 |
| AMEX60DDU001029662 | LOC106512310[nr] |
| AMEX60DD024726 | PRKD2 |
| AMEX60DDU001004702 | AMEX60DDU001004702 |
| AMEX60DD019067 | AMEX60DD019067 |
| AMEX60DD044076 | AMEX60DD044076 |
| AMEX60DD008285 | D9C73_028124[nr] |
| AMEX60DD029984 | FKBP11 |
| AMEX60DD043484 | PPP1R3B |
| AMEX60DDU001028626 | AMEX60DDU001028626 |
| AMEX60DD055570 | TTN |
| AMEX60DD014826 | LOC115593839[nr] |
| AMEX60DDU001007118 | AMEX60DDU001007118 |
| AMEX60DDU001036627 | AMEX60DDU001036627 |
| AMEX60DD017134 | CYBA |
| AMEX60DD044343 | FOCAD |
| AMEX60DD010425 | LOC114021929[nr]\|TRIM11[hs] |
| AMEX60DDU001023784 | AMEX60DDU001023784 |
| AMEX60DD049372 | MPHOSPH8 |
| AMEX60DDU001009037 | LOC104638415[nr]\|SCAPER[hs] |
| AMEX60DDU001015002 | AMEX60DDU001015002 |
| AMEX60DDU001020699 | AMEX60DDU001020699 |
| AMEX60DDU001025814 | AMEX60DDU001025814 |
| AMEX60DD054669 | SMG8 |
| AMEX60DDU001028683 | AMEX60DDU001028683 |
| AMEX60DDU001030111 | LOC115371064[nr] |
| AMEX60DD033926 | AMEX60DD033926 |
| AMEX60DD025776 | AMEX60DD025776 |
| AMEX60DDU001009902 | AMEX60DDU001009902 |
| AMEX60DD032160 | LOC113651754[nr]\|LOC105373926[hs] |
| AMEX60DD014935 | LOC102563590[nr]\|HERC6[hs] |
| AMEX60DDU001012466 | AP5Z1 |
| AMEX60DDU001023967 | AMEX60DDU001023967 |
| AMEX60DD015090 | CHRNB2 |
| AMEX60DDU001006427 | AMEX60DDU001006427 |
| AMEX60DDU001002321 | LOC115090287[nr] |
| AMEX60DDU001012720 | LOC102461666[nr] |
| AMEX60DD010904 | LOC104307440[nr] |
| AMEX60DDU001040106 | AMEX60DDU001040106 |
| AMEX60DD038207 | AMEX60DD038207 |
| AMEX60DDU001033299 | AMEX60DDU001033299 |
| AMEX60DD032055 | MAN2B1 |
| AMEX60DD042515 | AMEX60DD042515 |

| | |
|---|---|
| AMEX60DD038052 | RPS5 |
| AMEX60DD044627 | NDRG1[hs] |
| AMEX60DD009812 | IFI35 |
| AMEX60DDU001010214 | AMEX60DDU001010214 |
| AMEX60DD034767 | AMEX60DD034767 |
| AMEX60DDU001016640 | LOC112117576[nr] |
| AMEX60DDU001010256 | AMEX60DDU001010256 |
| AMEX60DDU001031792 | AMEX60DDU001031792 |
| AMEX60DD042824 | DTWD2 |
| AMEX60DDU001038215 | LOC115084588[nr] |
| AMEX60DD032178 | TRIP10 |
| AMEX60DDU001013767 | LOC100491442[nr] |
| AMEX60DD009045 | AMEX60DD009045 |
| AMEX60DD047959 | RBBP7 |
| AMEX60DD030530 | AMEX60DD030530 |
| AMEX60DDU001039302 | AMEX60DDU001039302 |
| AMEX60DD010610 | PRRC2A |
| AMEX60DDU001040858 | AMEX60DDU001040858 |
| AMEX60DD008820 | LOC115533525[nr]\|HARBI1[hs] |
| AMEX60DD044604 | AMEX60DD044604 |
| AMEX60DD034102 | SMPDL3A |
| AMEX60DD009328 | HAUS4 |
| AMEX60DD028454 | PIGT |
| AMEX60DDU001037125 | AMEX60DDU001037125 |
| AMEX60DD043410 | CCDC171 |
| AMEX60DDU001022648 | AMEX60DDU001022648 |
| AMEX60DD015446 | TMEM208 |
| AMEX60DD052071 | LOC115076503[nr] |
| AMEX60DDU001001069 | LOC112547415[nr] |
| AMEX60DD043733 | DR999_PMT14783[nr] |
| AMEX60DDU001036991 | AMEX60DDU001036991 |
| AMEX60DDU001023137 | TSC22D2 |
| AMEX60DDU001015918 | AMEX60DDU001015918 |
| AMEX60DD046398 | CPXM1[nr]\|CPXM2[hs] |
| AMEX60DD045105 | LOC115462687[nr]\|LRAT[hs] |
| AMEX60DDU001014661 | AMEX60DDU001014661 |
| AMEX60DDU001004736 | AMEX60DDU001004736 |
| AMEX60DD001172 | AMEX60DD001172 |
| AMEX60DDU001038893 | AMEX60DDU001038893 |
| AMEX60DD046661 | HTRA2[nr] |
| AMEX60DD052103 | AMEX60DD052103 |
| AMEX60DD001494 | AB205_0208550[nr]\|POMK[hs] |
| AMEX60DDU001013426 | AMEX60DDU001013426 |
| AMEX60DD045294 | SAP30.S[nr]\|SAP30[hs] |
| AMEX60DD014955 | RIIAD1 |

| | |
| --- | --- |
| AMEX60DD011688 | DGLUCY |
| AMEX60DD010999 | LOC101027287[nr]\|SGPP1[hs] |
| AMEX60DD025278 | DR999_PMT04637[nr]\|PROX1[hs] |
| AMEX60DD039865 | ASZ78_016188[nr]\|PREX2[hs] |
| AMEX60DD028278 | SETD1A |
| AMEX60DDU001024143 | AMEX60DDU001024143 |
| AMEX60DDU001013133 | AMEX60DDU001013133 |
| AMEX60DD011708 | KIAA0586 |
| AMEX60DDU001006191 | LOC111559199[nr] |
| AMEX60DD007410 | FAM3C |
| AMEX60DDU001030454 | AMEX60DDU001030454 |
| AMEX60DDU001013676 | AMEX60DDU001013676 |
| AMEX60DDU001023224 | AMEX60DDU001023224 |
| AMEX60DDU001021154 | D4764_06G0009800[nr]\|PSMB3[hs] |
| AMEX60DDU001028466 | LOC115087034[nr] |
| AMEX60DD035263 | AMEX60DD035263 |
| AMEX60DDU001000316 | AMEX60DDU001000316 |
| AMEX60DD043126 | AMEX60DD043126 |
| AMEX60DD048304 | AMEX60DD048304 |
| AMEX60DD049016 | AMEX60DD049016 |
| AMEX60DD027591 | AMEX60DD027591 |
| AMEX60DD036628 | LOC103281413[nr] |
| AMEX60DD012843 | NYAP1 |
| AMEX60DD055860 | NEB |
| AMEX60DDU001018208 | AMEX60DDU001018208 |
| AMEX60DD034049 | AMEX60DD034049 |
| AMEX60DD010357 | E1301_TTI005140[nr] |
| AMEX60DDU001007061 | RAB2B |
| AMEX60DDU001014461 | LOC113073888[nr] |
| AMEX60DDU001011096 | AMEX60DDU001011096 |
| AMEX60DDU001008805 | LOC116219103[nr] |
| AMEX60DD045682 | TBC1D1 |
| AMEX60DD036412 | RNF8 |
| AMEX60DD043739 | PAQR3 |
| AMEX60DD047058 | MAEL |
| AMEX60DDU001006431 | SACS |
| AMEX60DD015144 | OTUD7B |
| AMEX60DD024911 | LOC106527161[nr] |
| AMEX60DD055968 | RAB3GAP1 |
| AMEX60DD006253 | HSPA14 |
| AMEX60DDU001033149 | AMEX60DDU001033149 |
| AMEX60DD053685 | ZW10 |
| AMEX60DDU001024665 | AMEX60DDU001024665 |
| AMEX60DD049837 | AMEX60DD049837 |
| AMEX60DDU001013299 | AMEX60DDU001013299 |

| | |
| --- | --- |
| AMEX60DD042798 | AMEX60DD042798 |
| AMEX60DDU001004248 | AMEX60DDU001004248 |
| AMEX60DDU001037308 | AMEX60DDU001037308 |
| AMEX60DD019877 | AMEX60DD019877 |
| AMEX60DD000664 | AMEX60DD000664 |
| AMEX60DDU001036911 | AMEX60DDU001036911 |
| AMEX60DDU001004428 | AMEX60DDU001004428 |
| AMEX60DD016500 | CUNH7ORF50[nr]\|C7ORF50[hs] |
| AMEX60DD015551 | LOC102562515[nr]\|CLEC18B[hs] |
| AMEX60DD028215 | LOC115094129[nr]\|TRIM69[hs] |
| AMEX60DD041058 | LOC115480847[nr] |
| AMEX60DD035972 | ZFP36L2 |
| AMEX60DD000812 | TCHP |
| AMEX60DD000708 | RPL6 |
| AMEX60DD031514 | FASN |
| AMEX60DDU001006519 | PARPI_0025344[nr] |
| AMEX60DD046035 | LETM1 |
| AMEX60DDU001014229 | AMEX60DDU001014229 |
| AMEX60DD043844 | LOC115092180[nr] |
| AMEX60DDU001005177 | AMEX60DDU001005177 |
| AMEX60DD049319 | SPATA13 |
| AMEX60DD016037 | AMEX60DD016037 |
| AMEX60DDU001029010 | AMEX60DDU001029010 |
| AMEX60DDU001030614 | AMEX60DDU001030614 |
| AMEX60DD042239 | LOC114668437[nr] |
| AMEX60DD006184 | AMEX60DD006184 |
| AMEX60DD020635 | THUMPD1 |
| AMEX60DD039784 | LOC111606787[nr] |
| AMEX60DD003881 | NEO1 |
| AMEX60DDU001040805 | AMEX60DDU001040805 |
| AMEX60DD006775 | AMEX60DD006775 |
| AMEX60DDU001027622 | AMEX60DDU001027622 |
| AMEX60DD018752 | RGS5 |
| AMEX60DD056188 | AMEX60DD056188 |
| AMEX60DD016255 | SCAF1.L[nr]\|SCAF1[hs] |
| AMEX60DD026528 | LOC115080317[nr]\|ZNF746[hs] |
| AMEX60DDU001038940 | AMEX60DDU001038940 |
| AMEX60DD030248 | LOC115475899[nr]\|PCDHGA6[hs] |
| AMEX60DD054927 | WDR81 |
| AMEX60DDU001011063 | AMEX60DDU001011063 |
| AMEX60DDU001014015 | D4764_0100850[nr] |
| AMEX60DDU001030523 | AMEX60DDU001030523 |
| AMEX60DDU001029649 | LOC106098505[nr] |
| AMEX60DD033171 | AMEX60DD033171 |
| AMEX60DDU001013242 | AMEX60DDU001013242 |

| | |
| --- | --- |
| AMEX60DDU001015894 | AMEX60DDU001015894 |
| AMEX60DDU001014053 | AMEX60DDU001014053 |
| AMEX60DDU001006078 | LOC108709541[nr] |
| AMEX60DD051497 | HP1BP3 |
| AMEX60DDU001040869 | AMEX60DDU001040869 |
| AMEX60DD041218 | AMEX60DD041218 |
| AMEX60DD048591 | GPR143[hs] |
| AMEX60DD045529 | CLOCK |
| AMEX60DD013139 | LOC108698892[nr]\|ERV3-2[hs] |
| AMEX60DD002776 | BMP1 |
| AMEX60DDU001016100 | AMEX60DDU001016100 |
| AMEX60DDU001013216 | AMEX60DDU001013216 |
| AMEX60DD031890 | CDC37 |
| AMEX60DD050089 | LOC115091554[nr]\|DCHS1[hs] |
| AMEX60DDU001033986 | AMEX60DDU001033986 |
| AMEX60DDU001012195 | AMEX60DDU001012195 |
| AMEX60DDU001024712 | AMEX60DDU001024712 |
| AMEX60DD020578 | LOC115076056[nr]\|ABCC1[hs] |
| AMEX60DD046773 | PWP2 |
| AMEX60DD009866 | GJC1 |
| AMEX60DD007286 | AMEX60DD007286 |
| AMEX60DD031539 | LOC115080317[nr]\|ZNF268[hs] |
| AMEX60DD014603 | AMEX60DD014603 |
| AMEX60DDU001039092 | LOC101944505[nr] |
| AMEX60DD037627 | HDX |
| AMEX60DDU001006234 | AMEX60DDU001006234 |
| AMEX60DD034185 | ZUP1[nr] |
| AMEX60DDU001000729 | AMEX60DDU001000729 |
| AMEX60DD054290 | LOC102461666[nr] |
| AMEX60DDU001004915 | LOC112543511[nr] |
| AMEX60DD004741 | COPB1 |
| AMEX60DD015130 | ANP32E |
| AMEX60DD029197 | SGSM3 |
| AMEX60DD010945 | AMEX60DD010945 |
| AMEX60DD012151 | DPH6 |
| AMEX60DD015708 | PRCC |
| AMEX60DD025718 | AMEX60DD025718 |
| AMEX60DD000634 | LOC115088534[nr]\|HARBI1[hs] |
| AMEX60DDU001001243 | LOC112545658[nr] |
| AMEX60DD049739 | EMSY |
| AMEX60DDU001013577 | AMEX60DDU001013577 |
| AMEX60DD035373 | AMEX60DD035373 |
| AMEX60DD047640 | ATP6AP2 |
| AMEX60DDU001036489 | AMEX60DDU001036489 |
| AMEX60DD053500 | SCN3B |

| | |
|---|---|
| AMEX60DDU001018120 | AMEX60DDU001018120 |
| AMEX60DDU001013656 | AMEX60DDU001013656 |
| AMEX60DD051156 | AMEX60DD051156 |
| AMEX60DD056617 | AMEX60DD056617 |
| AMEX60DD027811 | AMEX60DD027811 |
| AMEX60DDU001019849 | AMEX60DDU001019849 |
| AMEX60DDU001037626 | AMEX60DDU001037626 |
| AMEX60DDU001033581 | LOC115074847[nr]\|TARS3[hs] |
| AMEX60DD051664 | DR999_PMT05006[nr]\|TYSND1[hs] |
| AMEX60DD011190 | LOC107299460[nr] |
| AMEX60DD012070 | LOC107117890[nr] |
| AMEX60DD046633 | LOC105293168[nr] |
| AMEX60DDU001021846 | UY3_18302[nr] |
| AMEX60DD009659 | LOC112120882[nr]\|BTN1A1[hs] |
| AMEX60DD007387 | GSTP1[nr] |
| AMEX60DD013509 | PWWP3A |
| AMEX60DD037123 | CHRDL1 |
| AMEX60DDU001034138 | AB205_0205320[nr] |
| AMEX60DD010542 | AMEX60DD010542 |
| AMEX60DDU001020570 | AMEX60DDU001020570 |
| AMEX60DD040180 | KCNS2 |
| AMEX60DDU001000767 | LOC112545658[nr] |
| AMEX60DDU001018506 | AMEX60DDU001018506 |
| AMEX60DDU001040416 | LOC102348975[nr] |
| AMEX60DD011144 | EIF2B2 |
| AMEX60DDU001009034 | LOC102461666[nr] |
| AMEX60DDU001020931 | AMEX60DDU001020931 |
| AMEX60DD018191 | PLPP6 |
| AMEX60DD009712 | MAPT |
| AMEX60DD001224 | KANSL3 |
| AMEX60DD047130 | LOC115076704[nr]\|C2CD2[hs] |
| AMEX60DDU001014131 | AMEX60DDU001014131 |
| AMEX60DD024904 | LOC115466416[nr] |
| AMEX60DD053995 | MSANTD2 |
| AMEX60DD042584 | AMEX60DD042584 |
| AMEX60DDU001004504 | AMEX60DDU001004504 |
| AMEX60DDU001041417 | AMEX60DDU001041417 |
| AMEX60DD010598 | CIRBP[nr] |
| AMEX60DD038477 | E2F3 |
| AMEX60DDU001042190 | LOC113050139[nr] |
| AMEX60DDU001013166 | AMEX60DDU001013166 |
| AMEX60DD045747 | AMEX60DD045747 |
| AMEX60DD039259 | RAB12[nr] |
| AMEX60DDU001001044 | AMEX60DDU001001044 |
| AMEX60DDU001035765 | AMEX60DDU001035765 |

| | |
|---|---|
| AMEX60DD012793 | AMEX60DD012793 |
| AMEX60DD014627 | AMEX60DD014627 |
| AMEX60DD018484 | AMEX60DD018484 |
| AMEX60DD019803 | AMEX60DD019803 |
| AMEX60DD010083 | P3H4 |
| AMEX60DD046126 | LOC102373329[nr]\|THNSL2[hs] |
| AMEX60DDU001013549 | AMEX60DDU001013549 |
| AMEX60DDU001032151 | AMEX60DDU001032151 |
| AMEX60DDU001002991 | AMEX60DDU001002991 |
| AMEX60DD035803 | ESF1 |
| AMEX60DDU001001719 | SNAP91 |
| AMEX60DD032174 | AMEX60DD032174 |
| AMEX60DD001920 | SIAH2 |
| AMEX60DD013179 | GPC2[nr]\|GPC6[hs] |
| AMEX60DD011779 | ZFP36L1 |
| AMEX60DD022421 | AMEX60DD022421 |
| AMEX60DDU001040718 | AMEX60DDU001040718 |
| AMEX60DDU001008557 | TAMM41 |
| AMEX60DDU001019098 | AMEX60DDU001019098 |
| AMEX60DD056552 | LOC102371443[nr]\|ZNF629[hs] |
| AMEX60DD011210 | PPP4R4 |
| AMEX60DDU001032025 | AMEX60DDU001032025 |
| AMEX60DDU001008431 | LOC112545154[nr] |
| AMEX60DDU001038601 | AMEX60DDU001038601 |
| AMEX60DDU001029145 | AMEX60DDU001029145 |
| AMEX60DD002844 | CUNH8ORF58[nr] |
| AMEX60DD054323 | SBDS[nr] |
| AMEX60DD043237 | C11H9ORF64[nr]\|C9ORF64[hs] |
| AMEX60DD025145 | LOC115098081[nr]\|MRPL11[hs] |
| AMEX60DD004745 | TUB |
| AMEX60DDU001017366 | AMEX60DDU001017366 |
| AMEX60DD015535 | AMEX60DD015535 |
| AMEX60DDU001040456 | LOC113651754[nr] |
| AMEX60DDU001036453 | AMEX60DDU001036453 |
| AMEX60DD021275 | ACAA1 |
| AMEX60DDU001000666 | AMEX60DDU001000666 |
| AMEX60DD011872 | L3HYPDH |
| AMEX60DDU001040941 | LOC115472519[nr] |
| AMEX60DD012189 | SCFD1 |
| AMEX60DD055438 | AMEX60DD055438 |
| AMEX60DDU001034397 | N338_07532[nr]\|USP10[hs] |
| AMEX60DDU001003172 | AMEX60DDU001003172 |
| AMEX60DDU001019899 | ROHU_007132[nr] |
| AMEX60DD055633 | KLHL41 |
| AMEX60DDU001010447 | AMEX60DDU001010447 |

| | |
|---|---|
| AMEX60DD054861 | SDF2 |
| AMEX60DD000119 | MMP17 |
| AMEX60DDU001030331 | AMEX60DDU001030331 |
| AMEX60DDU001041085 | AMEX60DDU001041085 |
| AMEX60DDU001004182 | AMEX60DDU001004182 |
| AMEX60DD051614 | TMEM150A |
| AMEX60DD046859 | WDR3 |
| AMEX60DD031513 | AMEX60DD031513 |
| AMEX60DD007626 | ATP2C1 |
| AMEX60DD020782 | HAGH |
| AMEX60DDU001037263 | AMEX60DDU001037263 |
| AMEX60DD012532 | AMEX60DD012532 |
| AMEX60DDU001027831 | AMEX60DDU001027831 |
| AMEX60DD019878 | ZSWIM5 |
| AMEX60DD015784 | LOC115080640[nr]\|LOC107984126[hs] |
| AMEX60DD025305 | AMEX60DD025305 |
| AMEX60DD056289 | LOC115473983[nr]\|CYP27A1[hs] |
| AMEX60DD026186 | AMEX60DD026186 |
| AMEX60DD011575 | TOGARAM1 |
| AMEX60DD011291 | NRXN3 |
| AMEX60DDU001014741 | AMEX60DDU001014741 |
| AMEX60DD045172 | RAPGEF2 |
| AMEX60DD006985 | LOC115477934[nr]\|PARP12[hs] |
| AMEX60DDU001003936 | LOC112546540[nr] |
| AMEX60DD047882 | ANKRD10 |
| AMEX60DDU001033372 | AMEX60DDU001033372 |
| AMEX60DD051954 | WAPL |
| AMEX60DD039206 | N/A |
| AMEX60DD054429 | MDH2 |
| AMEX60DDU001004164 | AMEX60DDU001004164 |
| AMEX60DDU001025634 | AMEX60DDU001025634 |
| AMEX60DD037044 | AMEX60DD037044 |
| AMEX60DD052894 | FBXW4 |
| AMEX60DD024609 | XB5959819[nr]\|GPR4[hs] |
| AMEX60DDU001039904 | AMEX60DDU001039904 |
| AMEX60DD025418 | LOC115098342[nr]\|PLD3[hs] |
| AMEX60DD021531 | HB-AM[nr] |
| AMEX60DD015179 | PEX11B |
| AMEX60DDU001041406 | AMEX60DDU001041406 |
| AMEX60DD017115 | GALNS |
| AMEX60DDU001019948 | LOC112545447[nr] |
| AMEX60DD030040 | ADAM19[nr] |
| AMEX60DDU001017283 | LOC112547415[nr] |
| AMEX60DD049648 | LOC102358225[nr]\|TMEM126A[hs] |
| AMEX60DDU001016183 | AMEX60DDU001016183 |

| | |
|---|---|
| AMEX60DD012443 | LOC103903545[nr]\|ZNF585B[hs] |
| AMEX60DDU001034778 | AMEX60DDU001034778 |
| AMEX60DDU001001632 | AMEX60DDU001001632 |
| AMEX60DD011746 | AMEX60DD011746 |
| AMEX60DD047778 | GTPBP6 |
| AMEX60DD021569 | KMT2C |
| AMEX60DD014932 | AMEX60DD014932 |
| AMEX60DD050398 | PLPP7 |
| AMEX60DDU001018372 | LOC115251677[nr] |
| AMEX60DD052784 | E1301_TTI023775[nr]\|LOC340211[hs] |
| AMEX60DDU001002901 | LOC109069697[nr] |
| AMEX60DDU001013185 | AMEX60DDU001013185 |
| AMEX60DD033859 | AMEX60DD033859 |
| AMEX60DD005001 | AMEX60DD005001 |
| AMEX60DD055365 | ADARB1 |
| AMEX60DD051945 | RTBDN[nr] |
| AMEX60DD008605 | LOC112126096[nr] |
| AMEX60DD006929 | HDHD5 |
| AMEX60DD031606 | AMEX60DD031606 |
| AMEX60DD044388 | DNAJC25 |
| AMEX60DD046779 | PDXK |
| AMEX60DD033500 | ZNF451 |
| AMEX60DDU001012185 | AMEX60DDU001012185 |
| AMEX60DD038955 | AMEX60DD038955 |
| AMEX60DD009711 | AMEX60DD009711 |
| AMEX60DDU001029474 | LOC107375903[nr] |
| AMEX60DDU001008254 | STK31 |
| AMEX60DD039010 | SEC61B |
| AMEX60DD009843 | AMEX60DD009843 |
| AMEX60DD005633 | GPN2 |
| AMEX60DD006387 | FGL2 |
| AMEX60DD004382 | LOC102946223[nr]\|USP6NL[hs] |
| AMEX60DD018337 | AMEX60DD018337 |
| AMEX60DDU001008397 | AMEX60DDU001008397 |
| AMEX60DD037650 | TSPAN6.S[nr]\|TSPAN6[hs] |
| AMEX60DD018050 | AMEX60DD018050 |
| AMEX60DD047210 | AMEX60DD047210 |
| AMEX60DD015407 | PSME3IP1[nr]\|FAM192BP[hs] |
| AMEX60DD053676 | LOC108697235[nr] |
| AMEX60DD010804 | TAPBP[nr] |
| AMEX60DDU001034327 | AMEX60DDU001034327 |
| AMEX60DDU001027104 | AMEX60DDU001027104 |
| AMEX60DDU001007536 | AMEX60DDU001007536 |
| AMEX60DD029920 | ESYT1 |
| AMEX60DDU001027026 | LOC103282875[nr] |

| | |
|---|---|
| AMEX60DD013320 | AMEX60DD013320 |
| AMEX60DD052010 | GHITM |
| AMEX60DD002411 | CCL20 |
| AMEX60DDU001001774 | AMEX60DDU001001774 |
| AMEX60DDU001030442 | LOC112547415[nr] |
| AMEX60DDU001017720 | LOC112546943[nr] |
| AMEX60DDU001026628 | LOC115097463[nr] |
| AMEX60DDU001016918 | AMEX60DDU001016918 |
| AMEX60DDU001013622 | LOC107585294[nr] |
| AMEX60DD034764 | SMIM26[nr] |
| AMEX60DDU001030230 | AMEX60DDU001030230 |
| AMEX60DDU001008004 | LOC115396492[nr] |
| AMEX60DD000777 | MVK |
| AMEX60DD010578 | LOC101935642[nr]\|BTN2A2[hs] |
| AMEX60DDU001011384 | AMEX60DDU001011384 |
| AMEX60DD051101 | CLCN6 |
| AMEX60DD055071 | PLEKHM3 |
| AMEX60DDU001017086 | DPX16_9931[nr] |
| AMEX60DD052768 | EDRF1 |
| AMEX60DD035050 | MORN2 |
| AMEX60DDU001037306 | AMEX60DDU001037306 |
| AMEX60DD028602 | TOP1 |
| AMEX60DDU001011955 | AMEX60DDU001011955 |
| AMEX60DDU001019783 | AMEX60DDU001019783 |
| AMEX60DDU001021739 | ROHU_014185[nr] |
| AMEX60DD003648 | CGNL1 |
| AMEX60DD042180 | EOD39_6952[nr] |
| AMEX60DD014520 | ZNF414 |
| AMEX60DD012404 | LOC114789697[nr]\|ZNF286A[hs] |
| AMEX60DDU001025410 | AMEX60DDU001025410 |
| AMEX60DD013882 | AMEX60DD013882 |
| AMEX60DD006274 | UY3_04262[nr]\|SELENOO[hs] |
| AMEX60DD004861 | PPFIBP2 |
| AMEX60DDU001031858 | AMEX60DDU001031858 |
| AMEX60DD019517 | USP24 |
| AMEX60DDU001032813 | AMEX60DDU001032813 |
| AMEX60DD006937 | BID[nr] |
| AMEX60DD047800 | CIP2A.L[nr]\|CIP2A[hs] |
| AMEX60DD016977 | DHODH |
| AMEX60DDU001032223 | AMEX60DDU001032223 |
| AMEX60DD028171 | A6R68_07109[nr]\|TMPRSS13[hs] |
| AMEX60DD049138 | ROHU_009882[nr]\|RTL1[hs] |
| AMEX60DD020201 | ZNF300[nr]\|ZNF268[hs] |
| AMEX60DD053631 | FOXRED1 |
| AMEX60DD011013 | MTHFD1 |

| | |
|---|---|
| AMEX60DD013105 | LOC111947684[nr] |
| AMEX60DD046981 | CCDC191 |
| AMEX60DD056812 | LOC107571010[nr]\|ZNF613[hs] |
| AMEX60DD014814 | AMEX60DD014814 |
| AMEX60DD024630 | AMEX60DD024630 |
| AMEX60DDU001005537 | AMEX60DDU001005537 |
| AMEX60DD056036 | TMEM37 |
| AMEX60DDU001034513 | AMEX60DDU001034513 |
| AMEX60DD018439 | STX18 |
| AMEX60DD000177 | AMEX60DD000177 |
| AMEX60DD046484 | LOC108802514[nr]\|ZNF268[hs] |
| AMEX60DDU001030559 | VMD2[nr] |
| AMEX60DDU001001268 | LOC116039121[nr]\|ERVW-1[hs] |
| AMEX60DD010524 | AMEX60DD010524 |
| AMEX60DD029028 | DNTS_021798[nr]\|CNOT6[hs] |
| AMEX60DDU001022870 | AMEX60DDU001022870 |
| AMEX60DD016780 | AMEX60DD016780 |
| AMEX60DD019327 | WDR78[nr]\|DNAI4[hs] |
| AMEX60DD049264 | AMEX60DD049264 |
| AMEX60DD052897 | LOC112545154[nr] |
| AMEX60DD000490 | UNC119B |
| AMEX60DD021626 | AMEX60DD021626 |
| AMEX60DD008505 | COPB2 |
| AMEX60DD022199 | DUS3L |
| AMEX60DDU001036731 | AMEX60DDU001036731 |
| AMEX60DD029871 | TIMELESS |
| AMEX60DDU001005058 | AMEX60DDU001005058 |
| AMEX60DD051600 | LOC101344787[nr] |
| AMEX60DD036538 | SRF |
| AMEX60DDU001013658 | AMEX60DDU001013658 |
| AMEX60DD041320 | LOC116077264[nr]\|CD300E[hs] |
| AMEX60DDU001041441 | AMEX60DDU001041441 |
| AMEX60DDU001034464 | AMEX60DDU001034464 |
| AMEX60DD012309 | AMEX60DD012309 |
| AMEX60DDU001034693 | LOC112543511[nr] |
| AMEX60DD046551 | LOC107983708[nr]\|ZNF182[hs] |
| AMEX60DDU001023687 | AMEX60DDU001023687 |
| AMEX60DD040548 | CCN4.L[nr]\|CCN4[hs] |
| AMEX60DD030885 | TSEN54 |
| AMEX60DD048142 | LOC104547552[nr]\|PDHA1[hs] |
| AMEX60DD014470 | AMEX60DD014470 |
| AMEX60DDU001012519 | AMEX60DDU001012519 |
| AMEX60DDU001026327 | AMEX60DDU001026327 |
| AMEX60DD034127 | LOC108701822[nr]\|TBC1D32[hs] |
| AMEX60DDU001038682 | LOC108396474[nr]\|GAN[hs] |

| | |
| --- | --- |
| AMEX60DD030131 | CD74 |
| AMEX60DDU001000654 | LOC114595149[nr] |
| AMEX60DDU001025818 | N/A |
| AMEX60DD006888 | IQSEC3 |
| AMEX60DD023859 | ACOX2 |
| AMEX60DD017237 | LOC115081040[nr]\|FUT2[hs] |
| AMEX60DD031118 | BPTF |
| AMEX60DD035331 | LOC104619847[nr]\|COG2[hs] |
| AMEX60DD028925 | LOC101350333[nr] |
| AMEX60DDU001023298 | ORF2[nr] |
| AMEX60DD006388 | FAM185A |
| AMEX60DDU001004481 | AMEX60DDU001004481 |
| AMEX60DD041358 | LOC115081290[nr] |
| AMEX60DD001068 | NUP133[nr]\|ACTC1[hs] |
| AMEX60DD054750 | DR999_PMT03808[nr]\|EMC6[hs] |
| AMEX60DDU001034547 | LOC113406115[nr] |
| AMEX60DD025430 | LOC102682342[nr]\|SLC10A3[hs] |
| AMEX60DDU001007686 | AMEX60DDU001007686 |
| AMEX60DD018362 | FMO3 |
| AMEX60DDU001037337 | AMEX60DDU001037337 |
| AMEX60DDU001017751 | AMEX60DDU001017751 |
| AMEX60DD035676 | RTN4 |
| AMEX60DD012199 | DTD2 |
| AMEX60DDU001035924 | LOC112547415[nr] |
| AMEX60DDU001007223 | ROCK1 |
| AMEX60DD031379 | RNF213 |
| AMEX60DD016430 | LOC100494342[nr] |
| AMEX60DD029407 | LOC115094265[nr]\|ZNF300[hs] |
| AMEX60DDU001019749 | LOC112545207[nr] |
| AMEX60DDU001004467 | AMEX60DDU001004467 |
| AMEX60DDU001029615 | AMEX60DDU001029615 |
| AMEX60DDU001030610 | ORF2P[nr] |
| AMEX60DD014304 | ZBTB7A |
| AMEX60DD044805 | NDUFC1[nr] |
| AMEX60DD006750 | SOX5 |
| AMEX60DDU001007599 | AMEX60DDU001007599 |
| AMEX60DDU001014824 | AMEX60DDU001014824 |
| AMEX60DD026462 | LOC114605696[nr]\|ZNF665[hs] |
| AMEX60DD023300 | LOC115091195[nr]\|LAMB2[hs] |
| AMEX60DDU001022857 | AMEX60DDU001022857 |
| AMEX60DD024567 | NUMBL[nr]\|NUMB[hs] |
| AMEX60DD011376 | TMEM251 |
| AMEX60DD014270 | AMEX60DD014270 |
| AMEX60DD039329 | DOK6 |
| AMEX60DDU001019653 | AMEX60DDU001019653 |

| | |
|---|---|
| AMEX60DD044020 | SPECC1[nr] |
| AMEX60DDU001003247 | AMEX60DDU001003247 |
| AMEX60DD039986 | ZNF704 |
| AMEX60DD034852 | LOC108261387[nr] |
| AMEX60DDU001000650 | LOC112844208[nr] |
| AMEX60DD043207 | CARNMT1[nr] |
| AMEX60DD054500 | AMEX60DD054500 |
| AMEX60DDU001026768 | LOC101103705[nr]\|ZNF33A[hs] |
| AMEX60DD023444 | SLC41A3[nr]\|SLC41A1[hs] |
| AMEX60DD023866 | N309_04908[nr] |
| AMEX60DD055218 | AMEX60DD055218 |
| AMEX60DDU001040284 | LOC103158893[nr]\|ASAP1[hs] |
| AMEX60DDU001004211 | LOC115426842[nr] |
| AMEX60DDU001007612 | UY3_00081[nr] |
| AMEX60DD010215 | OSBPL7 |
| AMEX60DDU001005421 | LOC114595149[nr] |
| AMEX60DDU001037679 | AMEX60DDU001037679 |
| AMEX60DD047472 | LOC115076606[nr]\|ABCC1[hs] |
| AMEX60DDU001023923 | AMEX60DDU001023923 |
| AMEX60DD022592 | DNAJC13[nr]\|FLJ25863[hs] |
| AMEX60DD022909 | AMEX60DD022909 |
| AMEX60DD029578 | NR1B3B[nr]\|RARG[hs] |
| AMEX60DD051237 | SDF4[nr] |
| AMEX60DDU001002292 | LOC102444972[nr] |
| AMEX60DD049019 | LPAR6.S[nr]\|LPAR6[hs] |
| AMEX60DD026194 | ND4 |
| AMEX60DDU001041578 | LOC112844208[nr] |
| AMEX60DD039704 | NPBWR1 |
| AMEX60DD003259 | OPA1[hs] |
| AMEX60DDU001017898 | AMEX60DDU001017898 |
| AMEX60DDU001017791 | LOC106702273[nr] |
| AMEX60DDU001003587 | AMEX60DDU001003587 |
| AMEX60DDU001004625 | ETAA1 |
| AMEX60DD029387 | AMEX60DD029387 |
| AMEX60DD028217 | MAPK7 |
| AMEX60DDU001040694 | LOC102361187[nr] |
| AMEX60DDU001007997 | AMEX60DDU001007997 |
| AMEX60DDU001017526 | AMEX60DDU001017526 |
| AMEX60DDU001024961 | AMEX60DDU001024961 |
| AMEX60DDU001004020 | TAF7L |
| AMEX60DD023685 | FAM120A |
| AMEX60DD015568 | AMEX60DD015568 |
| AMEX60DD023334 | AMEX60DD023334 |
| AMEX60DDU001003778 | L1TD1[nr] |
| AMEX60DD042704 | AMEX60DD042704 |

| | |
|---|---|
| AMEX60DD011123 | SLC35F4[nr] |
| AMEX60DD042912 | AMEX60DD042912 |
| AMEX60DD040221 | AMEX60DD040221 |
| AMEX60DD042016 | AMEX60DD042016 |
| AMEX60DD003011 | AMEX60DD003011 |
| AMEX60DD007570 | CRELD2 |
| AMEX60DD006993 | DR999_PMT14835[nr]\|KIAA1549[hs] |
| AMEX60DD038933 | BAG1 |
| AMEX60DD046832 | AMEX60DD046832 |
| AMEX60DDU001036542 | AMEX60DDU001036542 |
| AMEX60DD051297 | FNDC10 |
| AMEX60DD008819 | MTCH1 |
| AMEX60DD050653 | RPL37 |
| AMEX60DDU001035591 | GSONMT00080545001[nr]\|HCG_1642748[hs] |
| AMEX60DD050186 | M91_05797[nr] |
| AMEX60DDU001002035 | AMEX60DDU001002035 |
| AMEX60DD040364 | RAD21 |
| AMEX60DD015659 | BCAR1 |
| AMEX60DD004768 | NRIP3 |
| AMEX60DDU001038630 | UY3_00081[nr] |
| AMEX60DD031484 | D9C73_028124[nr] |
| AMEX60DDU001025224 | AMEX60DDU001025224 |
| AMEX60DD042674 | AMEX60DD042674 |
| AMEX60DDU001017983 | LOC112545658[nr] |
| AMEX60DD042123 | DR999_PMT00536[nr]\|SLC38A9[hs] |
| AMEX60DD044870 | AXRNBP[nr] |
| AMEX60DD040973 | AMEX60DD040973 |
| AMEX60DD042799 | LOC112958894[nr]\|TMED7[hs] |
| AMEX60DD014145 | AMEX60DD014145 |
| AMEX60DDU001025623 | AMEX60DDU001025623 |
| AMEX60DD034046 | ARMC2 |
| AMEX60DDU001015005 | AMEX60DDU001015005 |
| AMEX60DD056027 | AMEX60DD056027 |
| AMEX60DD041766 | AMEX60DD041766 |
| AMEX60DD052482 | ANK3[nr]\|SLC16A9[hs] |
| AMEX60DDU001014898 | AMEX60DDU001014898 |
| AMEX60DDU001027526 | MTRES1 |
| AMEX60DD020232 | LOC104260263[nr]\|PGAP6[hs] |
| AMEX60DD050860 | LOC101932914[nr]\|FCN1[hs] |
| AMEX60DDU001009960 | PARPI_0023711[nr] |
| AMEX60DD054777 | LOC108707937[nr]\|ADORA2B[hs] |
| AMEX60DD024180 | SEMA3B[nr] |
| AMEX60DD040881 | LOC114199491[nr]\|ZNF84[hs] |
| AMEX60DD056510 | LOC102932778[nr]\|ZNF850[hs] |
| AMEX60DD051139 | AMEX60DD051139 |

| | |
| --- | --- |
| AMEX60DD023303 | LOC115091197[nr]\|SLC6A8[hs] |
| AMEX60DDU001016866 | LOC104531588[nr]\|SIRT6[hs] |
| AMEX60DDU001035589 | LOC496091[nr]\|RTL1[hs] |
| AMEX60DD005770 | AMEX60DD005770 |
| AMEX60DDU001026463 | D4764_15G0009230[nr] |
| AMEX60DD018461 | IMP3 |
| AMEX60DD053727 | LOC115074560[nr] |
| AMEX60DD003010 | AMEX60DD003010 |
| AMEX60DD021250 | ERI2 |
| AMEX60DDU001016463 | AMEX60DDU001016463 |
| AMEX60DD011832 | PYGL[nr] |
| AMEX60DD050097 | LOC115091739[nr] |
| AMEX60DD009536 | ZFHX2 |
| AMEX60DD031209 | ABCA5 |
| AMEX60DD030240 | LOC107982772[nr]\|PCDHGA3[hs] |
| AMEX60DD046881 | AMEX60DD046881 |
| AMEX60DD024474 | CCDC97 |
| AMEX60DDU001004842 | LOC112544649[nr] |
| AMEX60DDU001030156 | AMEX60DDU001030156 |
| AMEX60DD006263 | ZNF800 |
| AMEX60DDU001022003 | LOC114595149[nr] |
| AMEX60DDU001018514 | AMEX60DDU001018514 |
| AMEX60DD005135 | GCN1[nr]\|RPLP0[hs] |
| AMEX60DD009963 | LOC102367500[nr] |
| AMEX60DDU001025075 | AMEX60DDU001025075 |
| AMEX60DD050202 | AMEX60DD050202 |
| AMEX60DDU001014374 | AMEX60DDU001014374 |
| AMEX60DDU001025266 | AMEX60DDU001025266 |
| AMEX60DD046218 | CUNH20ORF194[nr]\|C20ORF194[hs] |
| AMEX60DDU001004059 | XELAEV_18005457MG[nr] |
| AMEX60DDU001008956 | AMEX60DDU001008956 |
| AMEX60DD050403 | UCK1 |
| AMEX60DDU001012299 | AMEX60DDU001012299 |
| AMEX60DDU001012938 | AMEX60DDU001012938 |
| AMEX60DDU001029709 | AMEX60DDU001029709 |
| AMEX60DDU001004889 | AMEX60DDU001004889 |
| AMEX60DDU001000431 | AMEX60DDU001000431 |
| AMEX60DD025716 | ACTB[nr]\|ACTG1[hs] |
| AMEX60DD027507 | LOC106702717[nr]\|LOC100130764[hs] |
| AMEX60DD004812 | EIF4G2 |
| AMEX60DD029369 | GALR3[nr]\|GALR2[hs] |
| AMEX60DD035441 | PPP4R3B |
| AMEX60DD026733 | M6PR |
| AMEX60DDU001033749 | LOC112544605[nr] |
| AMEX60DDU001013263 | AMEX60DDU001013263 |

| | |
|---|---|
| AMEX60DD004944 | AMEX60DD004944 |
| AMEX60DD000049 | AMEX60DD000049 |
| AMEX60DD005246 | AMEX60DD005246 |
| AMEX60DD008102 | AMEX60DD008102 |
| AMEX60DDU001004436 | AMEX60DDU001004436 |
| AMEX60DDU001036819 | AMEX60DDU001036819 |
| AMEX60DD054196 | CASTOR2 |
| AMEX60DD001140 | AMEX60DD001140 |
| AMEX60DDU001005148 | LOC115076606[nr]\|ABCC2[hs] |
| AMEX60DD024595 | AMEX60DD024595 |
| AMEX60DD018588 | ABL2 |
| AMEX60DD019786 | UQCRH[nr] |
| AMEX60DDU001039465 | AMEX60DDU001039465 |
| AMEX60DD028169 | RNF112 |
| AMEX60DD020181 | LOC108803380[nr]\|PRDM9[hs] |
| AMEX60DD050498 | ZBTB43 |
| AMEX60DD012179 | AMEX60DD012179 |
| AMEX60DDU001017666 | AMEX60DDU001017666 |
| AMEX60DDU001000108 | DPX16_9931[nr] |
| AMEX60DDU001002573 | AMEX60DDU001002573 |
| AMEX60DDU001018193 | B3GAT2 |
| AMEX60DDU001040138 | AMEX60DDU001040138 |
| AMEX60DD015143 | AMEX60DD015143 |
| AMEX60DD019518 | AMEX60DD019518 |
| AMEX60DD021470 | AMEX60DD021470 |
| AMEX60DD015696 | NTRK1 |
| AMEX60DDU001011784 | LOC106705746[nr]\|LOC105373926[hs] |
| AMEX60DDU001015840 | AMEX60DDU001015840 |
| AMEX60DDU001026008 | AMEX60DDU001026008 |
| AMEX60DD007412 | PTPRZ1[nr] |
| AMEX60DDU001032424 | LOC114664399[nr]\|KCNJ3[hs] |
| AMEX60DD005712 | TRIM63 |
| AMEX60DDU001021606 | LOC102461666[nr] |
| AMEX60DD038496 | KDM1B |
| AMEX60DD050283 | C8H9ORF16[nr]\|C9ORF16[hs] |
| AMEX60DDU001009434 | AMEX60DDU001009434 |
| AMEX60DD023594 | AMEX60DD023594 |
| AMEX60DDU001037366 | AMEX60DDU001037366 |
| AMEX60DD009614 | AMEX60DD009614 |
| AMEX60DD020788 | MEIOB |
| AMEX60DD019936 | DPH2 |
| AMEX60DD040371 | AMEX60DD040371 |
| AMEX60DD020402 | AMEX60DD020402 |
| AMEX60DD018230 | LOC104384078[nr]\|TNR[hs] |
| AMEX60DDU001006506 | LOC112545447[nr] |

| | |
|---|---|
| AMEX60DD037705 | DIAPH2[hs] |
| AMEX60DDU001005874 | AMEX60DDU001005874 |
| AMEX60DD051886 | AIFM2 |
| AMEX60DD023007 | LOC115464552[nr]\|ZNF783[hs] |
| AMEX60DDU001021199 | AMEX60DDU001021199 |
| AMEX60DD031020 | TMEM100 |
| AMEX60DDU001019240 | AMEX60DDU001019240 |
| AMEX60DDU001007451 | AMEX60DDU001007451 |
| AMEX60DDU001001033 | AMEX60DDU001001033 |
| AMEX60DD015237 | CMC2 |
| AMEX60DD028932 | UBE2B |
| AMEX60DD008176 | CPM[nr] |
| AMEX60DD049766 | P2RY6 |
| AMEX60DDU001028262 | AMEX60DDU001028262 |
| AMEX60DD037865 | AIFM1 |
| AMEX60DD006591 | CUNH12ORF4[nr]\|C12ORF4[hs] |
| AMEX60DD030992 | LOC109070290[nr]\|SPAG9[hs] |
| AMEX60DD037130 | AMEX60DD037130 |
| AMEX60DDU001041207 | D4764_09G0009520[nr] |
| AMEX60DDU001005563 | AMEX60DDU001005563 |
| AMEX60DDU001030803 | AMEX60DDU001030803 |
| AMEX60DDU001000706 | LOC112543511[nr] |
| AMEX60DD029714 | GPR182 |
| AMEX60DDU001030794 | AMEX60DDU001030794 |
| AMEX60DDU001020229 | AMEX60DDU001020229 |
| AMEX60DDU001002259 | AMEX60DDU001002259 |
| AMEX60DDU001024053 | LOC111606787[nr]\|ENV[hs] |
| AMEX60DDU001008200 | DOT1L |
| AMEX60DDU001038127 | AMEX60DDU001038127 |
| AMEX60DD040984 | AMEX60DD040984 |
| AMEX60DD013930 | MAU2 |
| AMEX60DD056723 | LOC114018329[nr]\|ZNF551[hs] |
| AMEX60DDU001037085 | AMEX60DDU001037085 |
| AMEX60DD000964 | TMEM62 |
| AMEX60DDU001013486 | E1301_TTI013651[nr] |
| AMEX60DD005600 | AMEX60DD005600 |
| AMEX60DD037980 | AMEX60DD037980 |
| AMEX60DDU001000369 | AMEX60DDU001000369 |
| AMEX60DD054035 | DR999_PMT10966[nr]\|HEPACAM[hs] |
| AMEX60DDU001006248 | AMEX60DDU001006248 |
| AMEX60DD037972 | TRANK1 |
| AMEX60DD048773 | PICK1 |
| AMEX60DD043860 | AB205_0030250[nr]\|HELQ[hs] |
| AMEX60DD049794 | LOC115091849[nr]\|UCP2[hs] |
| AMEX60DD023522 | THUMPD3 |

| | |
|---|---|
| AMEX60DD032608 | MAPRE3 |
| AMEX60DDU001016010 | D9C73_028283[nr]\|RTL1[hs] |
| AMEX60DDU001039918 | AMEX60DDU001039918 |
| AMEX60DD014616 | LOC115479509[nr]\|GZMB[hs] |
| AMEX60DDU001012346 | AMEX60DDU001012346 |
| AMEX60DD030827 | RNF157 |
| AMEX60DD025190 | POLA2 |
| AMEX60DD028821 | LOC104951079[nr] |
| AMEX60DDU001038903 | PARPI_0032059[nr] |
| AMEX60DDU001011778 | AMEX60DDU001011778 |
| AMEX60DD004663 | SPTY2D1 |
| AMEX60DD049110 | RGCC[nr] |
| AMEX60DD040958 | AMEX60DD040958 |
| AMEX60DD001319 | LOC108785592[nr] |
| AMEX60DDU001015500 | AMEX60DDU001015500 |
| AMEX60DD000593 | OGFOD2 |
| AMEX60DDU001016162 | AMEX60DDU001016162 |
| AMEX60DD048401 | PCYT1B |
| AMEX60DDU001012769 | LOC102079249[nr] |
| AMEX60DDU001004047 | AMEX60DDU001004047 |
| AMEX60DD020210 | AMEX60DD020210 |
| AMEX60DD009735 | TANC2 |
| AMEX60DD029178 | PHF5A[nr] |
| AMEX60DD016301 | PNKP |
| AMEX60DD000480 | AMEX60DD000480 |
| AMEX60DD035765 | H671_6G15708[nr]\|SNAP25[hs] |
| AMEX60DD004250 | AMEX60DD004250 |
| AMEX60DD051617 | NFKB2 |
| AMEX60DDU001019859 | TREES_T100008186[nr]\|UBA6[hs] |
| AMEX60DD055867 | RND3 |
| AMEX60DD055527 | PCNT |
| AMEX60DDU001020777 | AMEX60DDU001020777 |
| AMEX60DDU001026947 | GSONMT00055939001[nr] |
| AMEX60DD018623 | RNASEL |
| AMEX60DD008744 | GRM4 |
| AMEX60DDU001014278 | TIMELESS[hs] |
| AMEX60DDU001030101 | AMEX60DDU001030101 |
| AMEX60DDU001015324 | AMEX60DDU001015324 |
| AMEX60DDU001009562 | LOC115815316[nr] |
| AMEX60DDU001025549 | LOC102461666[nr] |
| AMEX60DD021421 | BFAR |
| AMEX60DD045493 | AMEX60DD045493 |
| AMEX60DDU001031154 | AMEX60DDU001031154 |
| AMEX60DD050553 | NEK6[nr] |
| AMEX60DD026935 | RPS21 |

| | |
|---|---|
| AMEX60DD043851 | FRMPD1 |
| AMEX60DDU001027116 | AMEX60DDU001027116 |
| AMEX60DD040723 | LOC115481167[nr]\|FEN1[hs] |
| AMEX60DDU001012249 | SYNRG |
| AMEX60DD001872 | AMEX60DD001872 |
| AMEX60DDU001000837 | AMEX60DDU001000837 |
| AMEX60DD033108 | TTC32 |
| AMEX60DD025847 | AMEX60DD025847 |
| AMEX60DD018199 | FMO5.2[nr]\|FMO5[hs] |
| AMEX60DD006782 | LOC104342632[nr]\|IRAG2[hs] |
| AMEX60DDU001004900 | AMEX60DDU001004900 |
| AMEX60DD011945 | MGA |
| AMEX60DD021863 | ABI1 |
| AMEX60DD015959 | RBM42 |
| AMEX60DDU001019211 | ROHU_010238[nr] |
| AMEX60DDU001008757 | ADIPOR1 |
| AMEX60DDU001033253 | AMEX60DDU001033253 |
| AMEX60DD036904 | RAB41[nr]\|RAB6B[hs] |
| AMEX60DD028881 | AMEX60DD028881 |
| AMEX60DD036483 | POLH |
| AMEX60DDU001033386 | UY3_00081[nr] |
| AMEX60DD053282 | ATE1 |
| AMEX60DD055704 | AMEX60DD055704 |
| AMEX60DDU001025363 | PARPI_0008722[nr] |
| AMEX60DD056111 | WWP1[hs] |
| AMEX60DD055878 | EPC2[nr] |
| AMEX60DDU001025440 | AMEX60DDU001025440 |
| AMEX60DD035352 | KIF26B |
| AMEX60DD054091 | MSI2L[nr]\|MSI2[hs] |
| AMEX60DDU001007687 | AMEX60DDU001007687 |
| AMEX60DDU001031385 | AMEX60DDU001031385 |
| AMEX60DDU001015110 | AMEX60DDU001015110 |
| AMEX60DD037680 | AMEX60DD037680 |
| AMEX60DD021564 | LOC115821825[nr] |
| AMEX60DD044354 | AMEX60DD044354 |
| AMEX60DDU001010546 | AMEX60DDU001010546 |
| AMEX60DDU001008436 | L345_15866[nr]\|CACNA1A[hs] |
| AMEX60DDU001041362 | ROHU_019343[nr]\|ENV[hs] |
| AMEX60DD019749 | AMEX60DD019749 |
| AMEX60DDU001033603 | AMEX60DDU001033603 |
| AMEX60DD026363 | AMEX60DD026363 |
| AMEX60DDU001002487 | DNAJC13[nr] |
| AMEX60DD050836 | STXBP1 |
| AMEX60DD015453 | KIAA0895L |
| AMEX60DDU001009640 | AMEX60DDU001009640 |

| | |
|---|---|
| AMEX60DD019828 | B4GALT2[hs] |
| AMEX60DD004828 | MICALCL |
| AMEX60DD003437 | MTFMT |
| AMEX60DD007962 | LOC114659254[nr] |
| AMEX60DDU001006178 | AMEX60DDU001006178 |
| AMEX60DD049806 | P4HA3 |
| AMEX60DD006791 | DR999_PMT19576[nr]\|ITFG2[hs] |
| AMEX60DD004985 | AMEX60DD004985 |
| AMEX60DDU001001889 | AMEX60DDU001001889 |
| AMEX60DDU001000899 | SCNM1[nr]\|TNFAIP8L2-SCNM1[hs] |
| AMEX60DDU001007396 | AMEX60DDU001007396 |
| AMEX60DDU001010628 | AMEX60DDU001010628 |
| AMEX60DDU001024797 | AMEX60DDU001024797 |
| AMEX60DDU001025933 | AMEX60DDU001025933 |
| AMEX60DDU001030979 | LOC106733090[nr] |
| AMEX60DD025913 | GRAP[nr]\|GRAPL[hs] |
| AMEX60DD036190 | AMEX60DD036190 |
| AMEX60DDU001029479 | AMEX60DDU001029479 |
| AMEX60DDU001038296 | PRDM9[nr] |
| AMEX60DD031838 | COL5A3 |
| AMEX60DDU001019275 | LOC109319854[nr] |
| AMEX60DD046125 | EOD39_20255[nr]\|THNSL2[hs] |
| AMEX60DD040858 | AMEX60DD040858 |
| AMEX60DD006216 | CCDC3 |
| AMEX60DDU001003218 | AMEX60DDU001003218 |
| AMEX60DDU001027224 | AMEX60DDU001027224 |
| AMEX60DD016972 | IST1.S[nr]\|IST1[hs] |
| AMEX60DD012435 | LOC107326772[nr]\|ZNF664[hs] |
| AMEX60DDU001015133 | AMEX60DDU001015133 |
| AMEX60DD020796 | AMEX60DD020796 |
| AMEX60DDU001023815 | AMEX60DDU001023815 |
| AMEX60DDU001000492 | AMEX60DDU001000492 |
| AMEX60DDU001000485 | AMEX60DDU001000485 |
| AMEX60DD016427 | LOC115080971[nr]\|SBK1[hs] |
| AMEX60DD006352 | DUSP6 |
| AMEX60DDU001000857 | AMEX60DDU001000857 |
| AMEX60DDU001017300 | AMEX60DDU001017300 |
| AMEX60DDU001029515 | E1301_TTI013099[nr] |
| AMEX60DDU001021091 | AMEX60DDU001021091 |
| AMEX60DD031210 | LOC103544483[nr]\|ABCA5[hs] |
| AMEX60DDU001038101 | AMEX60DDU001038101 |
| AMEX60DD045076 | TLR2[hs] |
| AMEX60DD037596 | LOC109300650[nr] |
| AMEX60DD044981 | AMEX60DD044981 |
| AMEX60DD022018 | CTNNB1 |

| | |
|---|---|
| AMEX60DD011718 | NEMF |
| AMEX60DD049207 | AMEX60DD049207 |
| AMEX60DDU001018292 | AMEX60DDU001018292 |
| AMEX60DDU001002999 | AMEX60DDU001002999 |
| AMEX60DD004547 | TSSC4 |
| AMEX60DDU001000315 | AMEX60DDU001000315 |
| AMEX60DD026920 | MTG2 |
| AMEX60DDU001033867 | AMEX60DDU001033867 |
| AMEX60DD035357 | AMEX60DD035357 |
| AMEX60DD004887 | DEPDC7 |
| AMEX60DD007259 | LOC115482310[nr]\|TMEM176B[hs] |
| AMEX60DD010784 | AMEX60DD010784 |
| AMEX60DD027922 | N/A |
| AMEX60DD011452 | FCF1 |
| AMEX60DDU001030452 | AMEX60DDU001030452 |
| AMEX60DDU001021672 | AMEX60DDU001021672 |
| AMEX60DDU001041171 | AMEX60DDU001041171 |
| AMEX60DD018391 | D4764_13G0012560[nr] |
| AMEX60DD045802 | NCAPG |
| AMEX60DD004420 | RPLP2[nr] |
| AMEX60DD045519 | AMEX60DD045519 |
| AMEX60DD043859 | GPAT3 |
| AMEX60DDU001016190 | AMEX60DDU001016190 |
| AMEX60DD008982 | AMEX60DD008982 |
| AMEX60DD052602 | AMEX60DD052602 |
| AMEX60DD001005 | AMEX60DD001005 |
| AMEX60DD033584 | AMEX60DD033584 |
| AMEX60DD042108 | AMEX60DD042108 |
| AMEX60DD050011 | AMEX60DD050011 |
| AMEX60DD021314 | SELENON |
| AMEX60DDU001024071 | NDUFA9[nr] |
| AMEX60DDU001017335 | AMEX60DDU001017335 |
| AMEX60DDU001003691 | LOC114595149[nr] |
| AMEX60DDU001009306 | AMEX60DDU001009306 |
| AMEX60DD004258 | SPG11 |
| AMEX60DD001450 | PARPI_0003670[nr]\|DPYSL2[hs] |
| AMEX60DD012389 | AMEX60DD012389 |
| AMEX60DDU001006364 | AMEX60DDU001006364 |
| AMEX60DD040457 | RNF139 |
| AMEX60DDU001021582 | AMEX60DDU001021582 |
| AMEX60DD005431 | SERINC2 |
| AMEX60DDU001016311 | AMEX60DDU001016311 |
| AMEX60DDU001022375 | AMEX60DDU001022375 |
| AMEX60DDU001025136 | LOC108697122[nr] |
| AMEX60DDU001001588 | AMEX60DDU001001588 |

| | |
|---|---|
| AMEX60DD035141 | AMEX60DD035141 |
| AMEX60DD005411 | FOXO6[nr]\|FOXO3[hs] |
| AMEX60DDU001020791 | AMEX60DDU001020791 |
| AMEX60DD025020 | LOC112114164[nr]\|HSA6077[hs] |
| AMEX60DD006685 | PLCZ1 |
| AMEX60DD038132 | AMEX60DD038132 |
| AMEX60DDU001004066 | POLB.S[nr]\|POLB[hs] |
| AMEX60DDU001011460 | SETD5[nr] |
| AMEX60DD047541 | DCAF6 |
| AMEX60DDU001001436 | LOC112543511[nr] |
| AMEX60DDU001001254 | AMEX60DDU001001254 |
| AMEX60DDU001025061 | LOC115422500[nr]\|HARBI1[hs] |
| AMEX60DD002001 | ITM2C |
| AMEX60DDU001027935 | AMEX60DDU001027935 |
| AMEX60DDU001023243 | SEMA4F |
| AMEX60DD019288 | LRRC7 |
| AMEX60DD036020 | MRPS10 |
| AMEX60DD004901 | EIF3M |
| AMEX60DDU001001567 | AMEX60DDU001001567 |
| AMEX60DDU001012949 | LOC106557355[nr] |
| AMEX60DD018387 | LOC115083327[nr] |
| AMEX60DDU001011214 | AMEX60DDU001011214 |
| AMEX60DD001455 | AMEX60DD001455 |
| AMEX60DDU001020179 | AMEX60DDU001020179 |
| AMEX60DDU001031465 | AMEX60DDU001031465 |
| AMEX60DD012065 | AMEX60DD012065 |
| AMEX60DD022764 | SGO1 |
| AMEX60DD012676 | AMEX60DD012676 |
| AMEX60DDU001012281 | LOC115090287[nr] |
| AMEX60DD004881 | AMEX60DD004881 |
| AMEX60DDU001005141 | LOC109070109[nr] |
| AMEX60DD010981 | LOC103216691[nr] |
| AMEX60DD016879 | LOC108176166[nr]\|LOC100289269[hs] |
| AMEX60DD011900 | LOC115460056[nr]\|HARBI1[hs] |
| AMEX60DD003177 | BCL6 |
| AMEX60DDU001026135 | AMEX60DDU001026135 |
| AMEX60DDU001008778 | AMEX60DDU001008778 |
| AMEX60DD025049 | AMEX60DD025049 |
| AMEX60DDU001001475 | AMEX60DDU001001475 |
| AMEX60DD045386 | AMEX60DD045386 |
| AMEX60DD009800 | NCL |
| AMEX60DDU001022660 | AMEX60DDU001022660 |
| AMEX60DDU001020279 | IP6K3[nr] |
| AMEX60DDU001037571 | AMEX60DDU001037571 |
| AMEX60DD025871 | LOC113637098[nr]\|OCM[hs] |

| | |
|---|---|
| AMEX60DDU001014990 | LOC107982642[nr] |
| AMEX60DD010761 | AMEX60DD010761 |
| AMEX60DD030425 | NPM1.S[nr]\|NPM1[hs] |
| AMEX60DD027132 | SNPH |
| AMEX60DDU001039246 | LOC111606787[nr]\|ENV[hs] |
| AMEX60DD033957 | SERPINA1.S[nr] |
| AMEX60DDU001019757 | AMEX60DDU001019757 |
| AMEX60DD007998 | DR999_PMT02098[nr]\|GTF3C6[hs] |
| AMEX60DDU001025968 | AMEX60DDU001025968 |
| AMEX60DD042794 | LOC110543357[nr]\|YTHDC2[hs] |
| AMEX60DD011111 | AMEX60DD011111 |
| AMEX60DDU001035133 | AMEX60DDU001035133 |
| AMEX60DDU001025402 | AMEX60DDU001025402 |
| AMEX60DDU001028072 | AMEX60DDU001028072 |
| AMEX60DD054521 | IFT22 |
| AMEX60DDU001001817 | AMEX60DDU001001817 |
| AMEX60DD030444 | AMEX60DD030444 |
| AMEX60DD006450 | AMEX60DD006450 |
| AMEX60DDU001020968 | AMEX60DDU001020968 |
| AMEX60DD042177 | LOC115462267[nr]\|ANTKMT[hs] |
| AMEX60DDU001013849 | AMEX60DDU001013849 |
| AMEX60DD027860 | NSD1 |
| AMEX60DD052131 | RCN2 |
| AMEX60DDU001017319 | AMEX60DDU001017319 |
| AMEX60DD012439 | LOC102459554[nr]\|ZNF248[hs] |
| AMEX60DD040902 | AMEX60DD040902 |
| AMEX60DD040924 | AMEX60DD040924 |
| AMEX60DD014432 | LOC102940551[nr]\|ZFAND5[hs] |
| AMEX60DDU001010390 | AMEX60DDU001010390 |
| AMEX60DD047190 | LRFN4B[nr] |
| AMEX60DDU001011462 | AMEX60DDU001011462 |
| AMEX60DDU001003806 | AMEX60DDU001003806 |
| AMEX60DD029538 | MAP3K12 |
| AMEX60DD014231 | LOC112545878[nr] |
| AMEX60DD027070 | DNAJC5 |
| AMEX60DD007907 | ARSA |
| AMEX60DDU001033305 | AMEX60DDU001033305 |
| AMEX60DD022235 | RBM48 |
| AMEX60DDU001018402 | AMEX60DDU001018402 |
| AMEX60DD052002 | SLC18A3 |
| AMEX60DD029426 | COL2A1[hs] |
| AMEX60DD054942 | AMEX60DD054942 |
| AMEX60DD018967 | AMEX60DD018967 |
| AMEX60DD015709 | HDGF |
| AMEX60DDU001013470 | LOC106732794[nr] |

| | |
| --- | --- |
| AMEX60DD034784 | LOC115088276[nr]\|TRDN[hs] |
| AMEX60DD044458 | LOC110083189[nr]\|NIPSNAP3A[hs] |
| AMEX60DD041000 | LOC101516079[nr] |
| AMEX60DDU001007026 | LOC108717559[nr] |
| AMEX60DDU001019629 | AMEX60DDU001019629 |
| AMEX60DD037528 | AMEX60DD037528 |
| AMEX60DDU001034272 | AMEX60DDU001034272 |
| AMEX60DDU001037747 | AMEX60DDU001037747 |
| AMEX60DDU001035217 | AMEX60DDU001035217 |
| AMEX60DD032706 | CLU |
| AMEX60DDU001014356 | AMEX60DDU001014356 |
| AMEX60DD011965 | HAUS2 |
| AMEX60DDU001039214 | LOC112543511[nr] |
| AMEX60DDU001026498 | XELAEV_18040385MG[nr] |
| AMEX60DD036493 | LLAP_545[nr]\|MAD2L1BP[hs] |
| AMEX60DD048145 | PDHA1 |
| AMEX60DD019921 | AMEX60DD019921 |
| AMEX60DD039427 | LPIN2 |
| AMEX60DDU001032568 | LOC113069710[nr] |
| AMEX60DDU001006261 | AMEX60DDU001006261 |
| AMEX60DDU001017280 | AMEX60DDU001017280 |
| AMEX60DD005196 | TP53I11 |
| AMEX60DDU001020607 | AMEX60DDU001020607 |
| AMEX60DDU001037927 | AMEX60DDU001037927 |
| AMEX60DDU001041233 | AMEX60DDU001041233 |
| AMEX60DD018240 | PAPPA2 |
| AMEX60DDU001016713 | AMEX60DDU001016713 |
| AMEX60DD002046 | LOC115457591[nr]\|MRPL24[hs] |
| AMEX60DD051033 | AMEX60DD051033 |
| AMEX60DD056157 | AMEX60DD056157 |
| AMEX60DDU001026626 | AMEX60DDU001026626 |
| AMEX60DDU001034167 | AMEX60DDU001034167 |
| AMEX60DD054879 | AMEX60DD054879 |
| AMEX60DD003394 | STARD5 |
| AMEX60DDU001001869 | AMEX60DDU001001869 |
| AMEX60DDU001005353 | AMEX60DDU001005353 |
| AMEX60DDU001034902 | LOC114440735[nr] |
| AMEX60DD043848 | AMEX60DD043848 |
| AMEX60DD030774 | MFSD11 |
| AMEX60DDU001036895 | AMEX60DDU001036895 |
| AMEX60DD037914 | UNKNOWN |
| AMEX60DDU001029936 | LOC107078102[nr] |
| AMEX60DDU001023139 | AMEX60DDU001023139 |
| AMEX60DDU001040434 | AMEX60DDU001040434 |
| AMEX60DD052730 | AMEX60DD052730 |

| | |
|---|---|
| AMEX60DD001417 | CDS2 |
| AMEX60DD000478 | AMEX60DD000478 |
| AMEX60DDU001014162 | AMEX60DDU001014162 |
| AMEX60DD040762 | LOC115481258[nr]\|EPPK1[hs] |
| AMEX60DDU001009139 | AMEX60DDU001009139 |
| AMEX60DDU001005689 | AMEX60DDU001005689 |
| AMEX60DD015922 | LOC115076136[nr]\|SIGLEC1[hs] |
| AMEX60DDU001011346 | CIB84_013195[nr] |
| AMEX60DDU001016788 | ROHU_035899[nr] |
| AMEX60DDU001030312 | LOC102461666[nr] |
| AMEX60DDU001020430 | DHX36.S[nr] |
| AMEX60DD035268 | CADR_000023283[nr] |
| AMEX60DD021541 | AMEX60DD021541 |
| AMEX60DD033701 | IBTK |
| AMEX60DD027220 | COMMD7 |
| AMEX60DD017022 | PDF |
| AMEX60DDU001001652 | AMEX60DDU001001652 |
| AMEX60DD007510 | CPNE8[hs] |
| AMEX60DDU001038080 | AMEX60DDU001038080 |
| AMEX60DDU001007644 | AMEX60DDU001007644 |
| AMEX60DD024352 | LRFN1 |
| AMEX60DD002879 | LLAP_10771[nr]\|AP3M2[hs] |
| AMEX60DD025080 | KCNK7[nr]\|KCNK1[hs] |
| AMEX60DDU001023778 | GSONMT00055939001[nr] |
| AMEX60DDU001005052 | AMEX60DDU001005052 |
| AMEX60DDU001041204 | AMEX60DDU001041204 |
| AMEX60DD011327 | YY1.S[nr]\|YY1[hs] |
| AMEX60DD049640 | N/A |
| AMEX60DDU001006482 | AMEX60DDU001006482 |
| AMEX60DDU001005830 | AMEX60DDU001005830 |
| AMEX60DDU001027357 | AMEX60DDU001027357 |
| AMEX60DDU001007154 | AMEX60DDU001007154 |
| AMEX60DD001603 | TBL1XR1 |
| AMEX60DDU001019921 | AMEX60DDU001019921 |
| AMEX60DD049707 | INTS4 |
| AMEX60DD049639 | EED |
| AMEX60DDU001003451 | AMEX60DDU001003451 |
| AMEX60DD029017 | AMEX60DD029017 |
| AMEX60DD051692 | ECD |
| AMEX60DD006324 | ASZ1 |
| AMEX60DD005615 | NCL |
| AMEX60DD024565 | COQ8B[nr]\|COQ8A[hs] |
| AMEX60DD018183 | C27H1ORF21[nr]\|C1ORF21[hs] |
| AMEX60DDU001037298 | AMEX60DDU001037298 |
| AMEX60DD025374 | LOC115480479[nr] |

| | |
|---|---|
| AMEX60DDU001014072 | AMEX60DDU001014072 |
| AMEX60DDU001024081 | AMEX60DDU001024081 |
| AMEX60DD028856 | AMEX60DD028856 |
| AMEX60DDU001039109 | LOC106098505[nr] |
| AMEX60DDU001028159 | AMEX60DDU001028159 |
| AMEX60DDU001032884 | AMEX60DDU001032884 |
| AMEX60DDU001037312 | AMEX60DDU001037312 |
| AMEX60DD014630 | LOC115637544[nr]\|ZNF3[hs] |
| AMEX60DD047545 | LOC107385082[nr] |
| AMEX60DD008715 | NGF |
| AMEX60DD052558 | RPP30 |
| AMEX60DD022952 | LOC108803380[nr] |
| AMEX60DDU001002494 | AMEX60DDU001002494 |
| AMEX60DDU001001354 | AMEX60DDU001001354 |
| AMEX60DD017043 | LOC114032244[nr]\|AFG3L2[hs] |
| AMEX60DD022626 | SH3BP5 |
| AMEX60DDU001000821 | LOC102461666[nr] |
| AMEX60DDU001031796 | AMEX60DDU001031796 |
| AMEX60DDU001020395 | AMEX60DDU001020395 |
| AMEX60DDU001005868 | LOC104641799[nr]\|CCDC88A[hs] |
| AMEX60DD034544 | NUP133[nr]\|ACTC1[hs] |
| AMEX60DD033109 | LOC108698306[nr] |
| AMEX60DD026633 | AMEX60DD026633 |
| AMEX60DD047506 | AMEX60DD047506 |
| AMEX60DD006376 | MAGI2 |
| AMEX60DDU001039063 | AMEX60DDU001039063 |
| AMEX60DDU001041165 | AMEX60DDU001041165 |
| AMEX60DD046428 | LOC115461233[nr] |
| AMEX60DD010206 | SP2 |
| AMEX60DD035964 | DYNC2LI1 |
| AMEX60DD049410 | DDX10 |
| AMEX60DD021341 | NUB1 |
| AMEX60DD042709 | FBXL17 |
| AMEX60DD050198 | LOC114789697[nr]\|ZNF420[hs] |
| AMEX60DDU001000749 | AMEX60DDU001000749 |
| AMEX60DDU001002812 | AMEX60DDU001002812 |
| AMEX60DD046480 | LOC115464298[nr]\|ZNF300[hs] |
| AMEX60DD025843 | LOC115076353[nr] |
| AMEX60DD011319 | CYP46A1.3.L[nr]\|CYP46A1[hs] |
| AMEX60DD046732 | LOC108697129[nr] |
| AMEX60DD023379 | AMEX60DD023379 |
| AMEX60DD010419 | LOC101942451[nr]\|TRIM39[hs] |
| AMEX60DD051073 | HDHD3 |
| AMEX60DDU001002413 | PDE4C[nr]\|PDE4D[hs] |
| AMEX60DDU001019386 | AMEX60DDU001019386 |

| | |
|---|---|
| AMEX60DDU001008831 | AMEX60DDU001008831 |
| AMEX60DDU001017613 | AMEX60DDU001017613 |
| AMEX60DD000494 | AMEX60DD000494 |
| AMEX60DD018365 | LOC103903545[nr]\|ZNF585B[hs] |
| AMEX60DD045123 | PALM[nr] |
| AMEX60DDU001032680 | AMEX60DDU001032680 |
| AMEX60DD034463 | AMEX60DD034463 |
| AMEX60DDU001007970 | LOC112546943[nr] |
| AMEX60DD033370 | ACP1 |
| AMEX60DD049646 | AMEX60DD049646 |
| AMEX60DD044647 | TBCK |
| AMEX60DD024219 | AMEX60DD024219 |
| AMEX60DD050111 | EOD39_6047[nr] |
| AMEX60DD042564 | DR999_PMT00624[nr]\|LYSMD3[hs] |
| AMEX60DDU001027460 | AMEX60DDU001027460 |
| AMEX60DDU001023136 | AMEX60DDU001023136 |
| AMEX60DD008444 | TCRA[hs] |
| AMEX60DDU001002992 | NEMF |
| AMEX60DD018490 | LOC112118229[nr]\|BRINP3[hs] |
| AMEX60DDU001016802 | AMEX60DDU001016802 |
| AMEX60DD030268 | LOC115777146[nr] |
| AMEX60DDU001021043 | AMEX60DDU001021043 |
| AMEX60DDU001022278 | AMEX60DDU001022278 |
| AMEX60DD000989 | LOC115100900[nr] |
| AMEX60DD054610 | APPBP2 |
| AMEX60DD049029 | SUCLA2 |
| AMEX60DDU001037104 | AMEX60DDU001037104 |
| AMEX60DD050433 | DDX31 |
| AMEX60DDU001005373 | AMEX60DDU001005373 |
| AMEX60DD045612 | LOC115462635[nr]\|KCTD8[hs] |
| AMEX60DD017193 | AMEX60DD017193 |
| AMEX60DD042091 | AMEX60DD042091 |
| AMEX60DDU001011511 | AMEX60DDU001011511 |
| AMEX60DD000454 | AMEX60DD000454 |
| AMEX60DDU001007186 | AMEX60DDU001007186 |
| AMEX60DDU001019053 | LOC106702552[nr] |
| AMEX60DD039898 | AMEX60DD039898 |
| AMEX60DD016822 | LOC115459153[nr]\|TTC24[hs] |
| AMEX60DD013966 | ARMC6 |
| AMEX60DDU001033629 | AMEX60DDU001033629 |
| AMEX60DD042293 | CDK7 |
| AMEX60DDU001001116 | AMEX60DDU001001116 |
| AMEX60DD003331 | SEMA4B |
| AMEX60DDU001017161 | LOC115403625[nr]\|ENV[hs] |
| AMEX60DD019624 | TXNDC12[hs] |

| | |
|---|---|
| AMEX60DD041144 | LOC108802774[nr]\|ZNF268[hs] |
| AMEX60DDU001018971 | AMEX60DDU001018971 |
| AMEX60DD021468 | LOC104632722[nr]\|ERCC4[hs] |
| AMEX60DDU001018271 | AMEX60DDU001018271 |
| AMEX60DD030394 | AMEX60DD030394 |
| AMEX60DD042308 | AMEX60DD042308 |
| AMEX60DDU001034091 | AMEX60DDU001034091 |
| AMEX60DD007751 | DR999_PMT14204[nr]\|GAS2L3[hs] |
| AMEX60DD000131 | MRPL40[nr]\|NLVCF[hs] |
| AMEX60DDU001019325 | LOC115097463[nr] |
| AMEX60DDU001024051 | LOC115088534[nr] |
| AMEX60DDU001039825 | AMEX60DDU001039825 |
| AMEX60DD031019 | MMD |
| AMEX60DD049182 | EXOSC8 |
| AMEX60DD021633 | NOM1.L[nr]\|NOM1[hs] |
| AMEX60DD011364 | AMEX60DD011364 |
| AMEX60DDU001002456 | LOC102461666[nr] |
| AMEX60DD056280 | USP37 |
| AMEX60DD019042 | GNG5 |
| AMEX60DD019037 | CTBS |
| AMEX60DDU001001600 | D4764_04G0009950[nr] |
| AMEX60DD013371 | RTL1[hs] |
| AMEX60DDU001016081 | NPSR1 |
| AMEX60DD043651 | EOD39_17634[nr] |
| AMEX60DD006597 | RMND1 |
| AMEX60DD026752 | LOC115078667[nr]\|SLC2A1[hs] |
| AMEX60DD041767 | AMEX60DD041767 |
| AMEX60DDU001023187 | AMEX60DDU001023187 |
| AMEX60DDU001041456 | AMEX60DDU001041456 |
| AMEX60DD016985 | DHX38 |
| AMEX60DDU001011722 | AMEX60DDU001011722 |
| AMEX60DDU001016715 | N/A |
| AMEX60DDU001015624 | AMEX60DDU001015624 |
| AMEX60DDU001041793 | GSONMT00047382001[nr]\|LOC340211[hs] |
| AMEX60DD028787 | RBM27[nr]\|POU4F3[hs] |
| AMEX60DD005936 | AGO4[nr] |
| AMEX60DDU001020110 | AMEX60DDU001020110 |
| AMEX60DD040697 | TSTA3[nr] |
| AMEX60DD050936 | AMEX60DD050936 |
| AMEX60DD012740 | CD68 |
| AMEX60DD006069 | EIF3I |
| AMEX60DDU001001548 | AMEX60DDU001001548 |
| AMEX60DDU001020073 | AMEX60DDU001020073 |
| AMEX60DDU001023216 | AMEX60DDU001023216 |
| AMEX60DD018635 | LOC106702679[nr]\|COL11A2[hs] |

| | |
|---|---|
| AMEX60DD008498 | AMEX60DD008498 |
| AMEX60DDU001034639 | AMEX60DDU001034639 |
| AMEX60DDU001020504 | AMEX60DDU001020504 |
| AMEX60DD015653 | AMEX60DD015653 |
| AMEX60DD002855 | GINS4 |
| AMEX60DDU001032098 | AMEX60DDU001032098 |
| AMEX60DD029258 | CBX7 |
| AMEX60DD047636 | LOC104250652[nr]\|USP9X[hs] |
| AMEX60DD019405 | TM2D1 |
| AMEX60DD007211 | AMEX60DD007211 |
| AMEX60DDU001012640 | LOC109110470[nr] |
| AMEX60DD015812 | LOC115083822[nr]\|ZNF480[hs] |
| AMEX60DDU001011795 | AMEX60DDU001011795 |
| AMEX60DD023883 | LOC115088534[nr] |
| AMEX60DD006789 | LOC115090682[nr]\|CYB5R3[hs] |
| AMEX60DD047728 | LOC115576546[nr] |
| AMEX60DD002925 | LOC115092825[nr]\|TSPAN15[hs] |
| AMEX60DD028468 | SH2B1[nr] |
| AMEX60DD053606 | AMEX60DD053606 |
| AMEX60DDU001017722 | AMEX60DDU001017722 |
| AMEX60DD017630 | Z043_115804[nr]\|CEBPA[hs] |
| AMEX60DDU001005025 | PHYPO_G00144010[nr] |
| AMEX60DD005582 | LOC113069710[nr] |
| AMEX60DD010252 | MLLT6 |
| AMEX60DDU001011257 | AMEX60DDU001011257 |
| AMEX60DD022971 | LOC114789635[nr] |
| AMEX60DD035214 | RIOX1[nr] |
| AMEX60DD035978 | AMEX60DD035978 |
| AMEX60DD041916 | NIPBL |
| AMEX60DD004622 | TKFC |
| AMEX60DDU001016746 | VMD2[nr] |
| AMEX60DDU001030635 | AMEX60DDU001030635 |
| AMEX60DD034951 | NUP43[nr] |
| AMEX60DDU001041026 | AMEX60DDU001041026 |
| AMEX60DD040865 | LOC101516079[nr]\|ZNF544[hs] |
| AMEX60DD012219 | BAZ1A |
| AMEX60DDU001018944 | LOC115088534[nr]\|HARBI1[hs] |
| AMEX60DD037198 | AMEX60DD037198 |
| AMEX60DDU001031685 | ROHU_016906[nr] |
| AMEX60DD003694 | ARPP19 |
| AMEX60DD010041 | GHDC |
| AMEX60DD051891 | LOC115469110[nr]\|HARBI1[hs] |
| AMEX60DDU001041536 | AMEX60DDU001041536 |
| AMEX60DDU001035482 | LOC106705811[nr] |
| AMEX60DDU001015401 | LOC115815443[nr] |

| | |
|---|---|
| AMEX60DDU001030031 | AMEX60DDU001030031 |
| AMEX60DDU001000884 | TNFAIP8L2.S[nr]\|TNFAIP8L2[hs] |
| AMEX60DDU001040326 | AMEX60DDU001040326 |
| AMEX60DD031364 | RNF213 |
| AMEX60DD030545 | AMEX60DD030545 |
| AMEX60DD032142 | DR999_PMT16386[nr]\|PODNL1[hs] |
| AMEX60DD044998 | AMEX60DD044998 |
| AMEX60DD056400 | CHPF |
| AMEX60DDU001037647 | LOC104951079[nr] |
| AMEX60DD030107 | LOC115080021[nr]\|PDGFRL[hs] |
| AMEX60DDU001021164 | AMEX60DDU001021164 |
| AMEX60DDU001015564 | AMEX60DDU001015564 |
| AMEX60DD032632 | LOC104542946[nr]\|HADHB[hs] |
| AMEX60DDU001035386 | LOC114552212[nr] |
| AMEX60DD007156 | LOC115461753[nr] |
| AMEX60DDU001012380 | LOC115403625[nr] |
| AMEX60DD047675 | D9C73_028119[nr]\|ERVI-1[hs] |
| AMEX60DDU001010898 | AMEX60DDU001010898 |
| AMEX60DDU001014265 | AMEX60DDU001014265 |
| AMEX60DD055334 | ARMC8 |
| AMEX60DD024983 | CCS |
| AMEX60DD030648 | AMEX60DD030648 |
| AMEX60DD030557 | LYPA_23C020153[nr] |
| AMEX60DD022371 | PDK4[nr] |
| AMEX60DDU001034641 | AMEX60DDU001034641 |
| AMEX60DDU001020959 | AMEX60DDU001020959 |
| AMEX60DD038658 | AMEX60DD038658 |
| AMEX60DD018061 | GSK3A[nr] |
| AMEX60DDU001024326 | AMEX60DDU001024326 |
| AMEX60DDU001025920 | AMEX60DDU001025920 |
| AMEX60DD009430 | UY3_01356[nr] |
| AMEX60DDU001009187 | AMEX60DDU001009187 |
| AMEX60DD018040 | LOC114602996[nr]\|CNFN[hs] |
| AMEX60DDU001003382 | LOC110071128[nr] |
| AMEX60DD045942 | AFAP1 |
| AMEX60DD007154 | ZFP91[nr] |
| AMEX60DD008936 | DPX16_12822[nr]\|LOC105373926[hs] |
| AMEX60DD050729 | LOC109978551[nr]\|SARDH[hs] |
| AMEX60DD044710 | AMEX60DD044710 |
| AMEX60DDU001014111 | LOC102461666[nr] |
| AMEX60DD008520 | IPO9 |
| AMEX60DDU001007609 | AMEX60DDU001007609 |
| AMEX60DD041751 | LOC106899105[nr]\|TSPAN3[hs] |
| AMEX60DDU001015020 | AMEX60DDU001015020 |
| AMEX60DDU001038373 | AMEX60DDU001038373 |

| | |
|---|---|
| AMEX60DD041200 | LOC101680184[nr]\|ZNF300[hs] |
| AMEX60DD019630 | LOC100336538[nr] |
| AMEX60DDU001024492 | ANXA11 |
| AMEX60DD043131 | DR999_PMT00819[nr]\|CBWD3[hs] |
| AMEX60DDU001027492 | LOC108705424[nr] |
| AMEX60DD016863 | FCER1G[nr] |
| AMEX60DDU001018334 | AMEX60DDU001018334 |
| AMEX60DDU001014511 | AMEX60DDU001014511 |
| AMEX60DDU001006796 | AMEX60DDU001006796 |
| AMEX60DD046964 | AMEX60DD046964 |
| AMEX60DDU001028280 | LOC106702022[nr]\|ENV[hs] |
| AMEX60DDU001024462 | AMEX60DDU001024462 |
| AMEX60DD024049 | HDAC11 |
| AMEX60DD012201 | ARHGAP5 |
| AMEX60DD032457 | LOC115370421[nr] |
| AMEX60DD054425 | TMEM120A |
| AMEX60DDU001018446 | AMEX60DDU001018446 |
| AMEX60DD026812 | AMEX60DD026812 |
| AMEX60DD046487 | LOC108415604[nr]\|ZNF268[hs] |
| AMEX60DDU001008553 | AMEX60DDU001008553 |
| AMEX60DD004101 | ALDH1A2 |
| AMEX60DD003544 | SNAPC5 |
| AMEX60DD028071 | MGC115163.L[nr]\|ELOVL4[hs] |
| AMEX60DD038308 | SSR1 |
| AMEX60DD034480 | CST7 |
| AMEX60DD044108 | LOC112111166[nr]\|NANS[hs] |
| AMEX60DDU001036976 | AMEX60DDU001036976 |
| AMEX60DD009157 | CCND3 |
| AMEX60DDU001032389 | AMEX60DDU001032389 |
| AMEX60DDU001036472 | LOC115370421[nr] |
| AMEX60DD032184 | LOC106731422[nr]\|TRIM27[hs] |
| AMEX60DD044433 | RPS12 |
| AMEX60DD031360 | RNF213 |
| AMEX60DD026048 | HSPA9 |
| AMEX60DD028402 | LOC115094221[nr]\|SLX1B[hs] |
| AMEX60DDU001007583 | AMEX60DDU001007583 |
| AMEX60DDU001024015 | AMEX60DDU001024015 |
| AMEX60DD040693 | EEF1D |
| AMEX60DDU001040007 | AMEX60DDU001040007 |
| AMEX60DDU001039716 | LOC103278924[nr] |
| AMEX60DDU001040207 | LOC111837892[nr] |
| AMEX60DDU001003585 | AMEX60DDU001003585 |
| AMEX60DD053351 | ACADSB |
| AMEX60DD014648 | LOC115480222[nr]\|TSPAN3[hs] |
| AMEX60DDU001000916 | SLC35E2B |

| | |
|---|---|
| AMEX60DD001876 | LOC112547415[nr] |
| AMEX60DDU001002636 | LOC115424892[nr] |
| AMEX60DDU001003811 | AMEX60DDU001003811 |
| AMEX60DD025313 | RCOR2 |
| AMEX60DD024574 | AMEX60DD024574 |
| AMEX60DDU001031441 | LOC115085847[nr]\|TRIM39[hs] |
| AMEX60DD026772 | LPCAT3 |
| AMEX60DDU001002525 | AMEX60DDU001002525 |
| AMEX60DD010458 | LOC115468251[nr]\|TRIM7[hs] |
| AMEX60DD003992 | CSK |
| AMEX60DD028543 | LOC108702766[nr]\|ROMO1[hs] |
| AMEX60DDU001028176 | AMEX60DDU001028176 |
| AMEX60DD038646 | RPL37A |
| AMEX60DD028546 | LOC115096919[nr]\|ARHGAP39[hs] |
| AMEX60DD054049 | TNFAIP1[nr] |
| AMEX60DDU001006802 | AMEX60DDU001006802 |
| AMEX60DDU001024872 | LOC107982642[nr] |
| AMEX60DD001485 | AMEX60DD001485 |
| AMEX60DDU001030494 | AMEX60DDU001030494 |
| AMEX60DDU001017980 | PARPI_0000816[nr] |
| AMEX60DDU001018807 | AMEX60DDU001018807 |
| AMEX60DD008447 | TRAV12-3[hs] |
| AMEX60DDU001019033 | AMEX60DDU001019033 |
| AMEX60DD024103 | NPRL2 |
| AMEX60DD002669 | AMEX60DD002669 |
| AMEX60DD049223 | STARD13[nr] |
| AMEX60DDU001007042 | AMEX60DDU001007042 |
| AMEX60DD019157 | LOC112121887[nr]\|CCDC18[hs] |
| AMEX60DD027487 | AMEX60DD027487 |
| AMEX60DDU001009017 | LOC115422500[nr]\|HARBI1[hs] |
| AMEX60DDU001018730 | AMEX60DDU001018730 |
| AMEX60DDU001013917 | AMEX60DDU001013917 |
| AMEX60DDU001017219 | LOC106578354[nr] |
| AMEX60DD000036 | SLC15A4 |
| AMEX60DD008549 | AMEX60DD008549 |
| AMEX60DD006549 | LOC102346348[nr] |
| AMEX60DD033225 | ROCK2 |
| AMEX60DD009216 | AMEX60DD009216 |
| AMEX60DD045379 | ENPP6 |
| AMEX60DD019643 | POL[nr]\|HCG_1642748[hs] |
| AMEX60DD020588 | NTAN1 |
| AMEX60DD036501 | LOC112547415[nr] |
| AMEX60DD052236 | AMEX60DD052236 |
| AMEX60DDU001020540 | AMEX60DDU001020540 |
| AMEX60DD003767 | FGF7 |

| | |
|---|---|
| AMEX60DDU001020692 | AMEX60DDU001020692 |
| AMEX60DDU001015448 | LOC112486878[nr] |
| AMEX60DD055205 | AMEX60DD055205 |
| AMEX60DDU001030310 | UY3_17442[nr] |
| AMEX60DD015023 | GATAD2B |
| AMEX60DD006540 | EOD39_9234[nr] |
| AMEX60DDU001002719 | AMEX60DDU001002719 |
| AMEX60DDU001014154 | AMEX60DDU001014154 |
| AMEX60DDU001024424 | LOC106965298[nr] |
| AMEX60DDU001007582 | AMEX60DDU001007582 |
| AMEX60DD025260 | NRXN2 |
| AMEX60DD016739 | LOC115470865[nr]\|CES1[hs] |
| AMEX60DD028518 | AMEX60DD028518 |
| AMEX60DDU001038499 | AMEX60DDU001038499 |
| AMEX60DD015617 | LDHD.L[nr]\|LDHD[hs] |
| AMEX60DD023370 | RAB7A |
| AMEX60DD020670 | LOC107388308[nr]\|H3-3A[hs] |
| AMEX60DDU001010047 | MSRB3 |
| AMEX60DDU001013001 | AMEX60DDU001013001 |
| AMEX60DD050082 | LOC102357459[nr]\|TRIM2[hs] |
| AMEX60DDU001031787 | AMEX60DDU001031787 |
| AMEX60DDU001016212 | LOC102461666[nr] |
| AMEX60DD023315 | IMPDH2 |
| AMEX60DDU001028739 | LOC115084588[nr] |
| AMEX60DDU001031821 | AMEX60DDU001031821 |
| AMEX60DDU001014277 | LOC102461666[nr] |
| AMEX60DD038564 | ACOT13.S[nr]\|ACOT13[hs] |
| AMEX60DDU001021090 | LOC103278924[nr]\|RTL1[hs] |
| AMEX60DD016415 | LOC105945665[nr]\|CD5L[hs] |
| AMEX60DDU001039750 | AMEX60DDU001039750 |
| AMEX60DDU001021840 | AMEX60DDU001021840 |
| AMEX60DD033745 | LOC115894791[nr] |
| AMEX60DDU001004532 | LOC115395558[nr] |
| AMEX60DDU001039632 | LOC102461666[nr] |
| AMEX60DDU001015006 | LOC108713802[nr] |
| AMEX60DD041527 | CCL19[nr] |
| AMEX60DD018354 | MYOC |
| AMEX60DD015457 | LOC115095290[nr]\|SEPTIN7[hs] |
| AMEX60DD002839 | SORBS3 |
| AMEX60DDU001027374 | MONAX_5E012328[nr]\|DYNC1I1[hs] |
| AMEX60DD024663 | LOC115073487[nr] |
| AMEX60DDU001015094 | LOC102202539[nr] |
| AMEX60DDU001005172 | LOC109047699[nr]\|HARBI1[hs] |
| AMEX60DDU001007334 | LOC102380972[nr] |
| AMEX60DDU001003028 | N300_12895[nr] |

| | |
| --- | --- |
| AMEX60DDU001006688 | AMEX60DDU001006688 |
| AMEX60DDU001007533 | DPY19L3[nr]\|MGC35440[hs] |
| AMEX60DD020340 | DECR2 |
| AMEX60DD030431 | AMEX60DD030431 |
| AMEX60DDU001014468 | AMEX60DDU001014468 |
| AMEX60DD018848 | DBT |
| AMEX60DDU001023463 | AMEX60DDU001023463 |
| AMEX60DD016339 | N/A |
| AMEX60DDU001007056 | AMEX60DDU001007056 |
| AMEX60DDU001003860 | AMEX60DDU001003860 |
| AMEX60DDU001005374 | AMEX60DDU001005374 |
| AMEX60DDU001008928 | PARPI_0011927[nr]\|ASIC2[hs] |
| AMEX60DD016900 | VMD2[nr] |
| AMEX60DDU001017404 | AMEX60DDU001017404 |
| AMEX60DD055051 | EEF1B2.L[nr]\|EEF1B2[hs] |
| AMEX60DD054305 | GUSB |
| AMEX60DDU001020198 | LOC102461666[nr] |
| AMEX60DD026431 | LOC115468190[nr]\|TRIM4[hs] |
| AMEX60DDU001034595 | AMEX60DDU001034595 |
| AMEX60DD033419 | LLAP_13302[nr]\|CSMD1[hs] |
| AMEX60DDU001025459 | AMEX60DDU001025459 |
| AMEX60DD026979 | AMEX60DD026979 |
| AMEX60DDU001001025 | LOC112545447[nr] |
| AMEX60DD040759 | NRBP2 |
| AMEX60DD001232 | LOC105903676[nr] |
| AMEX60DDU001006492 | PARPI_0016114[nr] |
| AMEX60DD018972 | AK5 |
| AMEX60DD030704 | NDEL1 |
| AMEX60DD020807 | RPS2 |
| AMEX60DD034060 | AMEX60DD034060 |
| AMEX60DDU001026165 | AMEX60DDU001026165 |
| AMEX60DDU001015376 | AMEX60DDU001015376 |
| AMEX60DD041683 | ATP5F1A |
| AMEX60DDU001004281 | AMEX60DDU001004281 |
| AMEX60DDU001042164 | AMEX60DDU001042164 |
| AMEX60DD001670 | AMEX60DD001670 |
| AMEX60DDU001039631 | AMEX60DDU001039631 |
| AMEX60DDU001004213 | AMEX60DDU001004213 |
| AMEX60DD012526 | SPEN |
| AMEX60DD000475 | LOC101388841[nr]\|EIF4ENIF1[hs] |
| AMEX60DDU001018020 | AMEX60DDU001018020 |
| AMEX60DD020008 | LOC108800051[nr] |
| AMEX60DD026831 | ATN1 |
| AMEX60DD052544 | ROHU_037325[nr] |
| AMEX60DD046122 | AMEX60DD046122 |

| | |
|---|---|
| AMEX60DDU001011910 | AMEX60DDU001011910 |
| AMEX60DD040136 | CCNE2 |
| AMEX60DD055517 | NDUFA10[nr] |
| AMEX60DDU001022133 | AMEX60DDU001022133 |
| AMEX60DDU001014751 | XELAEV_18004848MG[nr] |
| AMEX60DDU001001423 | AMEX60DDU001001423 |
| AMEX60DD036711 | AMEX60DD036711 |
| AMEX60DDU001036099 | AMEX60DDU001036099 |
| AMEX60DDU001003395 | AMEX60DDU001003395 |
| AMEX60DD038630 | LLAP_5831[nr]\|PHLPP1[hs] |
| AMEX60DDU001038618 | AMEX60DDU001038618 |
| AMEX60DDU001036964 | AMEX60DDU001036964 |
| AMEX60DDU001029897 | AMEX60DDU001029897 |
| AMEX60DD022458 | ANKMY2 |
| AMEX60DD046659 | LOC106609568[nr]\|HCG22[hs] |
| AMEX60DD049869 | LOC115082568[nr]\|LRTOMT[hs] |
| AMEX60DD020644 | PDPK1 |
| AMEX60DD044988 | AMEX60DD044988 |
| AMEX60DDU001024740 | AMEX60DDU001024740 |
| AMEX60DD035617 | DR999_PMT15274[nr]\|SERTAD2[hs] |
| AMEX60DDU001010348 | D9C73_028124[nr] |
| AMEX60DDU001037758 | VMD2[nr] |
| AMEX60DD049882 | LOC108803087[nr]\|ART5[hs] |
| AMEX60DD029667 | LOC115087673[nr]\|METTL7A[hs] |
| AMEX60DDU001025990 | AMEX60DDU001025990 |
| AMEX60DD053437 | PRDM9 |
| AMEX60DDU001037966 | AMEX60DDU001037966 |
| AMEX60DDU001008860 | AMEX60DDU001008860 |
| AMEX60DDU001027408 | AMEX60DDU001027408 |
| AMEX60DD038971 | LOC108719064[nr]\|FRRS1L[hs] |
| AMEX60DDU001033169 | AMEX60DDU001033169 |
| AMEX60DDU001033717 | AMEX60DDU001033717 |
| AMEX60DD011494 | DDHD1 |
| AMEX60DD034122 | TBC1D32 |
| AMEX60DD014114 | AMEX60DD014114 |
| AMEX60DD056602 | LOC114595149[nr] |
| AMEX60DDU001004654 | AMEX60DDU001004654 |
| AMEX60DD039723 | A6R68_11754[nr]\|XKR4[hs] |
| AMEX60DD024166 | RASSF1 |
| AMEX60DDU001027964 | AMEX60DDU001027964 |
| AMEX60DDU001013270 | AMEX60DDU001013270 |
| AMEX60DD011659 | TDP1 |
| AMEX60DDU001020380 | AMEX60DDU001020380 |
| AMEX60DD046879 | CD101[nr]\|IGSF3[hs] |
| AMEX60DDU001033819 | AMEX60DDU001033819 |

| | |
|---|---|
| AMEX60DD044646 | AIMP1 |
| AMEX60DDU001009398 | AMEX60DDU001009398 |
| AMEX60DD056084 | CCDC14 |
| AMEX60DD049845 | AMEX60DD049845 |
| AMEX60DDU001005798 | AMEX60DDU001005798 |
| AMEX60DD055196 | NEMP2 |
| AMEX60DD008773 | SCUBE3 |
| AMEX60DDU001005368 | AMEX60DDU001005368 |
| AMEX60DDU001018089 | AMEX60DDU001018089 |
| AMEX60DD029914 | S10AB[nr]\|S100A11[hs] |
| AMEX60DD024119 | AMEX60DD024119 |
| AMEX60DD032461 | WDR3[nr]\|LOC100130764[hs] |
| AMEX60DD045625 | BEND4 |
| AMEX60DDU001031884 | LOC102461666[nr] |
| AMEX60DD017293 | AMEX60DD017293 |
| AMEX60DD009220 | LOC111942226[nr]\|AMPD2[hs] |
| AMEX60DDU001027644 | LOC115396492[nr] |
| AMEX60DDU001038723 | LOC109200410[nr]\|LOC105373926[hs] |
| AMEX60DD003749 | AMEX60DD003749 |
| AMEX60DDU001039329 | AMEX60DDU001039329 |
| AMEX60DDU001041323 | AMEX60DDU001041323 |
| AMEX60DDU001014722 | AMEX60DDU001014722 |
| AMEX60DD006670 | AMEX60DD006670 |
| AMEX60DDU001025834 | AMEX60DDU001025834 |
| AMEX60DD048503 | TRAPPC2 |
| AMEX60DD040475 | LOC115480287[nr]\|UQCR11[hs] |
| AMEX60DD019995 | MUTYH |
| AMEX60DD011853 | TRMT5 |
| AMEX60DD054817 | TAOK1 |
| AMEX60DD033523 | PHF3 |
| AMEX60DDU001005750 | LOC102461666[nr] |
| AMEX60DDU001017877 | AMEX60DDU001017877 |
| AMEX60DD050437 | AK8.L[nr] |
| AMEX60DD044242 | SEC24D |
| AMEX60DDU001039260 | LOC112545658[nr] |
| AMEX60DD036046 | DPX16_17940[nr] |
| AMEX60DD040523 | AMEX60DD040523 |
| AMEX60DDU001011662 | AMEX60DDU001011662 |
| AMEX60DDU001029143 | AMEX60DDU001029143 |
| AMEX60DD003324 | LOC106591837[nr] |
| AMEX60DD014817 | MSTO1 |
| AMEX60DDU001013578 | AMEX60DDU001013578 |
| AMEX60DD054165 | MYBBP1A[nr] |
| AMEX60DD021255 | LYRM1 |
| AMEX60DD031288 | DNAI2[hs] |

| | |
|---|---|
| AMEX60DD030030 | UBLCP1 |
| AMEX60DD021982 | RAPGEF5 |
| AMEX60DD002714 | WDR33 |
| AMEX60DD035963 | DYNC2LI1[nr]\|DKFZP564A033[hs] |
| AMEX60DD016285 | AB205_0041070[nr]\|CPT1C[hs] |
| AMEX60DD025604 | NT5DC2 |
| AMEX60DD008127 | RBM17 |
| AMEX60DD024391 | LOC112115427[nr]\|TMEM87A[hs] |
| AMEX60DD010473 | LOC114651256[nr]\|PSMB7[hs] |
| AMEX60DDU001001768 | AMEX60DDU001001768 |
| AMEX60DD027873 | DBN1[nr] |
| AMEX60DDU001024966 | AMEX60DDU001024966 |
| AMEX60DDU001034465 | UY3_07366[nr] |
| AMEX60DDU001020111 | LOC108797154[nr] |
| AMEX60DDU001028167 | AMEX60DDU001028167 |
| AMEX60DDU001030407 | AMEX60DDU001030407 |
| AMEX60DD053167 | N/A |
| AMEX60DD048995 | KCNRG.L[nr]\|KCNRG[hs] |
| AMEX60DD015816 | LOC115080317[nr]\|ZNF250[hs] |
| AMEX60DD007536 | AMEX60DD007536 |
| AMEX60DDU001026120 | AMEX60DDU001026120 |
| AMEX60DD014430 | LOC114435122[nr]\|ABHD17A[hs] |
| AMEX60DD013340 | TMEM107 |
| AMEX60DD024560 | C11H19ORF54[nr]\|C19ORF54[hs] |
| AMEX60DDU001005988 | AMEX60DDU001005988 |
| AMEX60DD029023 | AMEX60DD029023 |
| AMEX60DDU001009847 | AMEX60DDU001009847 |
| AMEX60DDU001024679 | AMEX60DDU001024679 |
| AMEX60DD035761 | E1301_TTI003913[nr] |
| AMEX60DD024229 | GPX1[nr] |
| AMEX60DD021143 | LOC115659049[nr]\|CYP3A43/CYP3A4[hs] |
| AMEX60DDU001009541 | LOC102461666[nr] |
| AMEX60DDU001027924 | AMEX60DDU001027924 |
| AMEX60DD037586 | AMEX60DD037586 |
| AMEX60DD018184 | TSEN15 |
| AMEX60DD005749 | AMEX60DD005749 |
| AMEX60DDU001042077 | LOC112547415[nr] |
| AMEX60DD022236 | EFCAB1 |
| AMEX60DDU001026372 | LOC109072201[nr] |
| AMEX60DD016263 | POLR2L[hs] |
| AMEX60DD048120 | ADGRG2 |
| AMEX60DDU001014245 | LOC106531777[nr] |
| AMEX60DD008518 | LOC104479357[nr]\|IPO9[hs] |
| AMEX60DD051718 | ALOX5 |
| AMEX60DD030867 | RECQL5 |

| | |
|---|---|
| AMEX60DD001162 | TCN2 |
| AMEX60DDU001036236 | AMEX60DDU001036236 |
| AMEX60DD054622 | BCAS3 |
| AMEX60DD015650 | CTCF.S[nr]\|CTCF[hs] |
| AMEX60DD041383 | E2I00_013987[nr]\|TPM2[hs] |
| AMEX60DD000692 | AMEX60DD000692 |
| AMEX60DDU001001877 | AMEX60DDU001001877 |
| AMEX60DD000605 | CIRBP[nr] |
| AMEX60DD036249 | CIAO2B |
| AMEX60DD019500 | AMEX60DD019500 |
| AMEX60DD048553 | AMEX60DD048553 |
| AMEX60DD052502 | AMEX60DD052502 |
| AMEX60DD049874 | RNF121 |
| AMEX60DDU001019806 | AMEX60DDU001019806 |
| AMEX60DD036824 | AMEX60DD036824 |
| AMEX60DD028987 | TRPC7 |
| AMEX60DD050518 | MAPKAP1 |
| AMEX60DD001768 | AMEX60DD001768 |
| AMEX60DD053831 | AMEX60DD053831 |
| AMEX60DDU001015144 | AMEX60DDU001015144 |
| AMEX60DDU001029382 | AMEX60DDU001029382 |
| AMEX60DDU001016572 | AMEX60DDU001016572 |
| AMEX60DD010581 | LOC115085847[nr]\|TRIM39[hs] |
| AMEX60DD010566 | LOC115468190[nr]\|TRIM39[hs] |
| AMEX60DDU001039556 | AMEX60DDU001039556 |
| AMEX60DDU001000095 | AMEX60DDU001000095 |
| AMEX60DDU001037098 | AMEX60DDU001037098 |
| AMEX60DDU001040132 | CD44 |
| AMEX60DDU001006200 | AMEX60DDU001006200 |
| AMEX60DDU001015719 | AMEX60DDU001015719 |
| AMEX60DDU001005107 | AMEX60DDU001005107 |
| AMEX60DD025534 | PFKFB1 |
| AMEX60DDU001040686 | AMEX60DDU001040686 |
| AMEX60DD025867 | CCZ1[nr]\|CCZ1B[hs] |
| AMEX60DDU001037536 | LOC107982642[nr] |
| AMEX60DDU001036329 | H355_000987[nr] |
| AMEX60DDU001021937 | LOC112544220[nr] |
| AMEX60DD028377 | NUDT9 |
| AMEX60DDU001027712 | AB205_0017970[nr] |
| AMEX60DDU001036267 | LOC114552212[nr] |
| AMEX60DDU001032567 | AMEX60DDU001032567 |
| AMEX60DDU001029042 | LOC112547415[nr] |
| AMEX60DDU001000301 | AMEX60DDU001000301 |
| AMEX60DDU001007058 | LOC100130764[hs] |
| AMEX60DDU001025816 | AMEX60DDU001025816 |

| | |
| --- | --- |
| AMEX60DD018985 | ST6GALNAC5 |
| AMEX60DD055577 | AMEX60DD055577 |
| AMEX60DDU001029791 | AMEX60DDU001029791 |
| AMEX60DD051288 | VWA1 |
| AMEX60DD015593 | LOC115088534[nr]\|HARBI1[hs] |
| AMEX60DD034345 | HBS1L[nr] |
| AMEX60DDU001008139 | AMEX60DDU001008139 |
| AMEX60DDU001025675 | AB205_0045360[nr] |
| AMEX60DD020392 | LOC109050023[nr]\|ATP6V0C[hs] |
| AMEX60DDU001013979 | ROHU_019343[nr] |
| AMEX60DD001735 | SKIL |
| AMEX60DD040372 | MED30 |
| AMEX60DD010011 | CNTNAP1 |
| AMEX60DD024108 | AMEX60DD024108 |
| AMEX60DD035974 | ROHU_019343[nr] |
| AMEX60DD053434 | AMEX60DD053434 |
| AMEX60DD037860 | LOC115078721[nr]\|TCAF2[hs] |
| AMEX60DD011409 | BN2614_LOCUS2[nr]\|ATG2B[hs] |
| AMEX60DDU001021919 | AMEX60DDU001021919 |
| AMEX60DDU001009651 | AMEX60DDU001009651 |
| AMEX60DD037152 | VBP1 |
| AMEX60DD027437 | AMEX60DD027437 |
| AMEX60DD039234 | AMEX60DD039234 |
| AMEX60DD044492 | AMEX60DD044492 |
| AMEX60DD052158 | AMEX60DD052158 |
| AMEX60DDU001016827 | AMEX60DDU001016827 |
| AMEX60DD046030 | LOC115396492[nr] |
| AMEX60DDU001037172 | AMEX60DDU001037172 |
| AMEX60DD025496 | IKBKG |
| AMEX60DD042759 | SRP19 |
| AMEX60DDU001013646 | AMEX60DDU001013646 |
| AMEX60DD051583 | AMEX60DD051583 |
| AMEX60DDU001001205 | AMEX60DDU001001205 |
| AMEX60DDU001005749 | AMEX60DDU001005749 |
| AMEX60DD021795 | KIF5B |
| AMEX60DD039618 | TRAPPC8 |
| AMEX60DD007302 | LOC115074985[nr]\|MLXIP[hs] |
| AMEX60DD032019 | TMED1 |
| AMEX60DD045870 | SRP9 |
| AMEX60DD056067 | SNX4 |
| AMEX60DDU001015362 | AMEX60DDU001015362 |
| AMEX60DDU001035294 | DPX16_17940[nr] |
| AMEX60DDU001006043 | AMEX60DDU001006043 |
| AMEX60DD005082 | AMEX60DD005082 |
| AMEX60DDU001029005 | LOC111946802[nr] |

| | |
|---|---|
| AMEX60DD035492 | CRNKL1 |
| AMEX60DD025409 | TTC9C |
| AMEX60DDU001035752 | AMEX60DDU001035752 |
| AMEX60DD027586 | SULF2 |
| AMEX60DD027904 | RMND5B |
| AMEX60DDU001005436 | LOC112547415[nr] |
| AMEX60DD029907 | ANKRD52 |
| AMEX60DD056700 | LOC115458147[nr]\|ZNF879[hs] |
| AMEX60DD030144 | PDGFRB |
| AMEX60DDU001012456 | AMEX60DDU001012456 |
| AMEX60DDU001020286 | AMEX60DDU001020286 |
| AMEX60DD038409 | LOC100080807[nr] |
| AMEX60DDU001013631 | LOC111192960[nr] |
| AMEX60DD001028 | TPCN1 |
| AMEX60DDU001004078 | AMEX60DDU001004078 |
| AMEX60DDU001017110 | AMEX60DDU001017110 |
| AMEX60DD004047 | LOC104479720[nr]\|SCAPER[hs] |
| AMEX60DDU001006284 | AMEX60DDU001006284 |
| AMEX60DD002948 | ZMAT4[hs] |
| AMEX60DDU001006584 | AMEX60DDU001006584 |
| AMEX60DD047213 | HLCS |
| AMEX60DDU001040999 | COG1 |
| AMEX60DD045322 | ASB5 |
| AMEX60DDU001006120 | LOC114865611[nr]\|ERV3-2[hs] |
| AMEX60DD008716 | C12H1ORF194[nr]\|C1ORF194[hs] |
| AMEX60DD050535 | AMEX60DD050535 |
| AMEX60DD030065 | AMEX60DD030065 |
| AMEX60DD029438 | SLC48A1 |
| AMEX60DD022679 | LOC110555508[nr]\|CMC1[hs] |
| AMEX60DDU001037116 | AMEX60DDU001037116 |
| AMEX60DDU001030827 | IP6K3[nr] |
| AMEX60DD032849 | LOC115815316[nr] |
| AMEX60DD030502 | L3MBTL2 |
| AMEX60DD019444 | FGGY |
| AMEX60DD029329 | RAC2 |
| AMEX60DD003941 | SNX33 |
| AMEX60DD004121 | UBE2Q2 |
| AMEX60DD024750 | HIF3A |
| AMEX60DD003817 | SHF |
| AMEX60DD031996 | ELAVL3 |
| AMEX60DDU001038244 | AMEX60DDU001038244 |
| AMEX60DD011087 | CKB[hs] |
| AMEX60DDU001030633 | AMEX60DDU001030633 |
| AMEX60DD024711 | NPAS1[nr]\|NPAS3[hs] |
| AMEX60DDU001023580 | AMEX60DDU001023580 |

| | |
| --- | --- |
| AMEX60DD038405 | LOC102448323[nr]\|NNMT[hs] |
| AMEX60DDU001035952 | HNRNPA1[nr] |
| AMEX60DD029414 | LOC115094349[nr]\|ZNF7[hs] |
| AMEX60DD006299 | TMEM168 |
| AMEX60DD024453 | B3GNT8[nr]\|HSA6077[hs] |
| AMEX60DD017722 | TOX3 |
| AMEX60DD020399 | LOC115075969[nr] |
| AMEX60DDU001032035 | AMEX60DDU001032035 |
| AMEX60DD002169 | DOCK10 |
| AMEX60DD006335 | THAP5[nr]\|DNAJB9[hs] |
| AMEX60DDU001038031 | AMEX60DDU001038031 |
| AMEX60DD017850 | NUP93 |
| AMEX60DDU001012589 | LOC112543511[nr] |
| AMEX60DD041910 | DR999_PMT05083[nr]\|RANBP3L[hs] |
| AMEX60DDU001022685 | AMEX60DDU001022685 |
| AMEX60DD024252 | RNF123 |
| AMEX60DD007419 | LOC113582182[nr]\|CADPS[hs] |
| AMEX60DDU001031916 | AMEX60DDU001031916 |
| AMEX60DDU001013910 | AMEX60DDU001013910 |
| AMEX60DD005439 | AMEX60DD005439 |
| AMEX60DDU001011730 | AMEX60DDU001011730 |
| AMEX60DD006334 | DNAJB9 |
| AMEX60DDU001025376 | AMEX60DDU001025376 |
| AMEX60DDU001007600 | AMEX60DDU001007600 |
| AMEX60DD049031 | LOC115790508[nr]\|ESD[hs] |
| AMEX60DDU001040863 | AMEX60DDU001040863 |
| AMEX60DD050291 | WDR34[nr]\|DYNC2I2[hs] |
| AMEX60DD000189 | AMEX60DD000189 |
| AMEX60DD018981 | AK5 |
| AMEX60DD026805 | AMEX60DD026805 |
| AMEX60DDU001019671 | AMEX60DDU001019671 |
| AMEX60DD055459 | COL6A3 |
| AMEX60DDU001034554 | AMEX60DDU001034554 |
| AMEX60DD049810 | DR999_PMT15873[nr]\|WDR73[hs] |
| AMEX60DD005016 | ZDHHC13 |
| AMEX60DD008636 | AMEX60DD008636 |
| AMEX60DDU001000103 | LOC106733090[nr] |
| AMEX60DD054499 | AMEX60DD054499 |
| AMEX60DDU001019507 | AMEX60DDU001019507 |
| AMEX60DD019154 | MTF2 |
| AMEX60DDU001037361 | LOC101944505[nr] |
| AMEX60DD049817 | RNF169 |
| AMEX60DD011280 | AMEX60DD011280 |
| AMEX60DD017805 | AMEX60DD017805 |
| AMEX60DDU001031148 | AMEX60DDU001031148 |

| | |
| --- | --- |
| AMEX60DDU001016582 | RTL1[hs] |
| AMEX60DDU001016361 | AMEX60DDU001016361 |
| AMEX60DDU001007231 | LOC102461666[nr] |
| AMEX60DDU001001026 | LOC104942223[nr] |
| AMEX60DD025782 | LRFN4B[nr]\|RTL1[hs] |
| AMEX60DD012771 | FXR2 |
| AMEX60DD000547 | LOC103774904[nr]\|NCOR2[hs] |
| AMEX60DDU001037937 | PARPI_0009050[nr] |
| AMEX60DDU001037561 | AMEX60DDU001037561 |
| AMEX60DD051301 | MIB2 |
| AMEX60DDU001000239 | LOC107298574[nr]\|AP2A2[hs] |
| AMEX60DD050627 | PSMD5 |
| AMEX60DD004761 | LOC115088534[nr]\|HARBI1[hs] |
| AMEX60DDU001030476 | AMEX60DDU001030476 |
| AMEX60DD055571 | PLEKHA3[nr]\|FLJ20067[hs] |
| AMEX60DD009527 | NGDN |
| AMEX60DDU001000792 | AMEX60DDU001000792 |
| AMEX60DDU001019724 | AMEX60DDU001019724 |
| AMEX60DD029552 | AMEX60DD029552 |
| AMEX60DD055706 | GPR155 |
| AMEX60DDU001038478 | AMEX60DDU001038478 |
| AMEX60DD006983 | LOC115090552[nr]\|PARP12[hs] |
| AMEX60DDU001041951 | ROHU_022208[nr] |
| AMEX60DD015030 | AMEX60DD015030 |
| AMEX60DD021193 | CHST12 |
| AMEX60DD002007 | LOC568735[nr] |
| AMEX60DDU001002254 | LOC107575093[nr] |
| AMEX60DD015105 | CA14 |
| AMEX60DDU001024666 | AMEX60DDU001024666 |
| AMEX60DDU001031881 | AMEX60DDU001031881 |
| AMEX60DD030355 | SLIT3 |
| AMEX60DD043011 | LOC102383157[nr]\|CNTNAP4[hs] |
| AMEX60DD004113 | GTF2A2 |
| AMEX60DD024695 | THAP8 |
| AMEX60DD008254 | NR2C1 |
| AMEX60DDU001022243 | AMEX60DDU001022243 |
| AMEX60DD024666 | DHX34 |
| AMEX60DDU001029339 | AMEX60DDU001029339 |
| AMEX60DD007235 | LOC115482310[nr] |
| AMEX60DD051353 | LOC115819469[nr] |
| AMEX60DD029019 | PHYKPL |
| AMEX60DD030604 | FOXK2 |
| AMEX60DD024951 | ANTXR2 |
| AMEX60DD004086 | CCNB2 |
| AMEX60DDU001016735 | AMEX60DDU001016735 |

| | |
|---|---|
| AMEX60DD028253 | TRIM69[hs] |
| AMEX60DDU001039327 | LOC102461666[nr] |
| AMEX60DD021180 | TTYH3 |
| AMEX60DDU001001291 | AMEX60DDU001001291 |
| AMEX60DDU001022646 | AMEX60DDU001022646 |
| AMEX60DD028780 | PPP2R2B |
| AMEX60DD034080 | QRSL1 |
| AMEX60DDU001009402 | LOC112546943[nr] |
| AMEX60DD000164 | DGCR8 |
| AMEX60DDU001030296 | AMEX60DDU001030296 |
| AMEX60DD006966 | DUSP16 |
| AMEX60DD041222 | LOC114595135[nr]\|ZNF850[hs] |
| AMEX60DDU001007685 | AMEX60DDU001007685 |
| AMEX60DD008403 | DRAM1 |
| AMEX60DD006783 | BCAT1 |
| AMEX60DD033321 | SOX11 |
| AMEX60DDU001004339 | AMEX60DDU001004339 |
| AMEX60DD021070 | LOC115096451[nr]\|COMT[hs] |
| AMEX60DDU001004271 | HGFAC[nr] |
| AMEX60DDU001030123 | AMEX60DDU001030123 |
| AMEX60DDU001038870 | AMEX60DDU001038870 |
| AMEX60DD040974 | AMEX60DD040974 |
| AMEX60DDU001010640 | AB205_0046470[nr]\|COL11A1[hs] |
| AMEX60DD004395 | IRF7 |
| AMEX60DD004361 | AMEX60DD004361 |
| AMEX60DD029622 | TFCP2.L[nr]\|TFCP2[hs] |
| AMEX60DD023552 | AMEX60DD023552 |
| AMEX60DD007035 | STMP1 |
| AMEX60DD029343 | AMEX60DD029343 |
| AMEX60DDU001011448 | LOC114595149[nr] |
| AMEX60DDU001016709 | AMEX60DDU001016709 |
| AMEX60DD008360 | LOC115090512[nr]\|GNPTAB[hs] |
| AMEX60DD037551 | LOC106731944[nr] |
| AMEX60DDU001039723 | LOC106731654[nr] |
| AMEX60DD017813 | ZNF182 |
| AMEX60DD010019 | MLX |
| AMEX60DD028934 | UY3_18302[nr] |
| AMEX60DD015494 | DR999_PMT17610[nr]\|MMP15[hs] |
| AMEX60DD038988 | LOC115460313[nr]\|BLOC1S4[hs] |
| AMEX60DD010898 | AMEX60DD010898 |
| AMEX60DDU001015477 | AMEX60DDU001015477 |
| AMEX60DD012475 | LOC100558833[nr]\|ZNF432[hs] |
| AMEX60DD029176 | TOB2[nr] |
| AMEX60DDU001007999 | AMEX60DDU001007999 |
| AMEX60DD034890 | QKI[nr] |

| | |
|---|---|
| AMEX60DD055909 | ZEB2 |
| AMEX60DDU001009119 | AMEX60DDU001009119 |
| AMEX60DDU001037658 | AMEX60DDU001037658 |
| AMEX60DDU001004195 | AMEX60DDU001004195 |
| AMEX60DD005320 | LOC115386053[nr]\|TMEM178B[hs] |
| AMEX60DDU001030564 | AMEX60DDU001030564 |
| AMEX60DDU001040024 | LOC115088534[nr]\|HARBI1[hs] |
| AMEX60DDU001040213 | PARPI_0009888[nr] |
| AMEX60DDU001022288 | AMEX60DDU001022288 |
| AMEX60DDU001015986 | AMEX60DDU001015986 |
| AMEX60DD001276 | LOC115469247[nr]\|PSAP[hs] |
| AMEX60DDU001031140 | AMEX60DDU001031140 |
| AMEX60DD044449 | AMEX60DD044449 |
| AMEX60DDU001033577 | AMEX60DDU001033577 |
| AMEX60DDU001038654 | LOC107125165[nr] |
| AMEX60DD009422 | AMEX60DD009422 |
| AMEX60DDU001000772 | LOC101944505[nr] |
| AMEX60DD054226 | CENPP |
| AMEX60DD011498 | SPINT1[nr] |
| AMEX60DDU001025683 | ROHU_019343[nr]\|ENV[hs] |
| AMEX60DD051401 | C15H1ORF174[nr]\|C1ORF174[hs] |
| AMEX60DD014668 | AMEX60DD014668 |
| AMEX60DDU001022534 | AMEX60DDU001022534 |
| AMEX60DD026284 | GSONMT00027580001[nr] |
| AMEX60DDU001032261 | RPL17L |
| AMEX60DD025312 | AMEX60DD025312 |
| AMEX60DDU001041475 | AMEX60DDU001041475 |
| AMEX60DDU001029211 | AMEX60DDU001029211 |
| AMEX60DDU001036948 | LOC102461666[nr] |
| AMEX60DDU001022626 | AMEX60DDU001022626 |
| AMEX60DD037652 | BCORL1[nr] |
| AMEX60DDU001035100 | AMEX60DDU001035100 |
| AMEX60DDU001031294 | AMEX60DDU001031294 |
| AMEX60DD040823 | AMEX60DD040823 |
| AMEX60DD003967 | AMEX60DD003967 |
| AMEX60DDU001003843 | VPS13D[nr]\|KIAA0453[hs] |
| AMEX60DDU001036988 | N/A |
| AMEX60DDU001026627 | AMEX60DDU001026627 |
| AMEX60DDU001006670 | LSM11 |
| AMEX60DD005618 | DR999_PMT03194[nr]\|WDTC1[hs] |
| AMEX60DD027780 | LOC115080062[nr] |
| AMEX60DDU001026942 | AMEX60DDU001026942 |
| AMEX60DDU001023478 | AMEX60DDU001023478 |
| AMEX60DDU001035251 | LOC108705424[nr] |
| AMEX60DDU001028511 | LOC102461666[nr] |

| | |
| --- | --- |
| AMEX60DDU001026379 | AMEX60DDU001026379 |
| AMEX60DDU001002406 | AMEX60DDU001002406 |
| AMEX60DD013506 | GAMT |
| AMEX60DD054671 | S100A10 |
| AMEX60DD007650 | PPFIA2 |
| AMEX60DD005283 | ARHGAP1 |
| AMEX60DD034824 | KMO |
| AMEX60DDU001009285 | AMEX60DDU001009285 |
| AMEX60DDU001012867 | LOC107575093[nr] |
| AMEX60DDU001007926 | LOC106909964[nr] |
| AMEX60DD029781 | LOC115418094[nr] |
| AMEX60DD044808 | LOC113746826[nr]\|LOC105373926[hs] |
| AMEX60DD002867 | LOC102366716[nr]\|INPP5A[hs] |
| AMEX60DD046662 | AUP1 |
| AMEX60DDU001026278 | LOC107575093[nr] |
| AMEX60DDU001039484 | AMEX60DDU001039484 |
| AMEX60DD032037 | QTRT1[hs] |
| AMEX60DDU001023809 | AMEX60DDU001023809 |
| AMEX60DD006235 | AMEX60DD006235 |
| AMEX60DD022273 | BET1 |
| AMEX60DDU001000856 | AMEX60DDU001000856 |
| AMEX60DDU001006729 | AMEX60DDU001006729 |
| AMEX60DDU001004170 | LOC112844208[nr] |
| AMEX60DDU001023575 | PEG10[hs] |
| AMEX60DD031119 | BPTF |
| AMEX60DDU001007879 | GSONMT00055939001[nr] |
| AMEX60DDU001035623 | AMEX60DDU001035623 |
| AMEX60DD042581 | FAM172A[nr] |
| AMEX60DD004141 | LOC114865611[nr]\|LOC105373926[hs] |
| AMEX60DD024499 | LOC115100714[nr]\|CYP2A13[hs] |
| AMEX60DD004953 | AMEX60DD004953 |
| AMEX60DDU001009094 | AMEX60DDU001009094 |
| AMEX60DDU001000835 | AMEX60DDU001000835 |
| AMEX60DD041187 | AMEX60DD041187 |
| AMEX60DDU001012658 | AMEX60DDU001012658 |
| AMEX60DDU001011397 | AMEX60DDU001011397 |
| AMEX60DDU001012779 | AMEX60DDU001012779 |
| AMEX60DDU001026464 | AMEX60DDU001026464 |
| AMEX60DD015488 | ZNF319 |
| AMEX60DDU001017127 | AMEX60DDU001017127 |
| AMEX60DD056110 | IQCB1 |
| AMEX60DDU001031384 | PARPI_0017348[nr] |
| AMEX60DD046858 | LOC104275400[nr]\|WDR3[hs] |
| AMEX60DD014981 | DUI87_11347[nr] |
| AMEX60DD015798 | LOC115094265[nr]\|ZNF282[hs] |

| | |
|---|---|
| AMEX60DDU001035586 | NAG13[hs] |
| AMEX60DDU001015035 | ROHU_019343[nr] |
| AMEX60DD023314 | QRICH1 |
| AMEX60DD042249 | NLN |
| AMEX60DD046800 | LOC104375462[nr]\|PKNOX1[hs] |
| AMEX60DD022631 | EAF1 |
| AMEX60DD024426 | GGN |
| AMEX60DD021042 | LOC115462388[nr]\|LHFPL3[hs] |
| AMEX60DD010751 | LSM2 |
| AMEX60DDU001027529 | AMEX60DDU001027529 |
| AMEX60DD046531 | AMEX60DD046531 |
| AMEX60DD000168 | AMEX60DD000168 |
| AMEX60DDU001027171 | AMEX60DDU001027171 |
| AMEX60DDU001018696 | AMEX60DDU001018696 |
| AMEX60DD008171 | USP6NL |
| AMEX60DD036446 | AMEX60DD036446 |
| AMEX60DD021186 | AMEX60DD021186 |
| AMEX60DDU001024596 | AMEX60DDU001024596 |
| AMEX60DDU001029270 | AMEX60DDU001029270 |
| AMEX60DD023297 | LOC115471994[nr]\|LAMB4[hs] |
| AMEX60DD013341 | RPL36A |
| AMEX60DDU001023377 | LLAP_14874[nr]\|PCMT1[hs] |
| AMEX60DDU001026678 | AMEX60DDU001026678 |
| AMEX60DD013999 | COPE |
| AMEX60DD040702 | ARHGAP39 |
| AMEX60DD004696 | ABCC8 |
| AMEX60DDU001015907 | AMEX60DDU001015907 |
| AMEX60DD015065 | HAX1 |
| AMEX60DDU001022958 | LOC102444972[nr] |
| AMEX60DDU001031262 | AMEX60DDU001031262 |
| AMEX60DD041568 | GALT |
| AMEX60DD005866 | GNL2 |
| AMEX60DD036807 | AMEX60DD036807 |
| AMEX60DD018267 | KLHL20 |
| AMEX60DD006362 | TMEM117 |
| AMEX60DDU001030730 | AMEX60DDU001030730 |
| AMEX60DDU001024779 | AMEX60DDU001024779 |
| AMEX60DD016499 | RPL28 |
| AMEX60DD009967 | ZNF652 |
| AMEX60DD008871 | LRIG2 |
| AMEX60DD051183 | GPR157 |
| AMEX60DD025613 | OPN1SW[hs] |
| AMEX60DD048602 | GPC6 |
| AMEX60DD039826 | AMEX60DD039826 |
| AMEX60DD040139 | NDUFAF6 |

| | |
| --- | --- |
| AMEX60DDU001028104 | AMEX60DDU001028104 |
| AMEX60DDU001020403 | AMEX60DDU001020403 |
| AMEX60DD031875 | S1PR5[nr]\|S1PR1[hs] |
| AMEX60DD014531 | MLLT1 |
| AMEX60DD025466 | LOC115463480[nr]\|TSPYL4[hs] |
| AMEX60DDU001031779 | AMEX60DDU001031779 |
| AMEX60DD030988 | WFIKKN2 |
| AMEX60DD007772 | BBS10 |
| AMEX60DD029541 | AMEX60DD029541 |
| AMEX60DDU001025554 | AMEX60DDU001025554 |
| AMEX60DD031272 | AMEX60DD031272 |
| AMEX60DDU001007784 | E1301_TTI023775[nr]\|NAG13[hs] |
| AMEX60DD041617 | KIAA1328 |
| AMEX60DD008728 | TSPO2[nr]\|TSPO[hs] |
| AMEX60DDU001035624 | LOC114595149[nr] |
| AMEX60DDU001036096 | AMEX60DDU001036096 |
| AMEX60DDU001010826 | AMEX60DDU001010826 |
| AMEX60DDU001004546 | LOC115080906[nr] |
| AMEX60DD039215 | LOC104376378[nr]\|FLJ13839[hs] |
| AMEX60DD021594 | HTR5A |
| AMEX60DD014310 | AMEX60DD014310 |
| AMEX60DD018854 | SASS6 |
| AMEX60DDU001015988 | AMEX60DDU001015988 |
| AMEX60DDU001037162 | LOC115108710[nr] |
| AMEX60DD023579 | AMEX60DD023579 |
| AMEX60DD005610 | FCN3 |
| AMEX60DD048664 | AMEX60DD048664 |
| AMEX60DD051155 | DFFA |
| AMEX60DD006921 | DCP1B |
| AMEX60DDU001006655 | AMEX60DDU001006655 |
| AMEX60DD040923 | AMEX60DD040923 |
| AMEX60DDU001009696 | AMEX60DDU001009696 |
| AMEX60DDU001005913 | XELAEV_18023478MG[nr] |
| AMEX60DDU001040806 | AMEX60DDU001040806 |
| AMEX60DD037814 | LOC115474223[nr] |
| AMEX60DD037000 | AMEX60DD037000 |
| AMEX60DDU001033925 | D4764_16G0004760[nr]\|TMEM161B[hs] |
| AMEX60DD054996 | ICA1L |
| AMEX60DD030062 | CNOT8 |
| AMEX60DDU001020501 | AMEX60DDU001020501 |
| AMEX60DDU001024350 | AMEX60DDU001024350 |
| AMEX60DD022240 | AMEX60DD022240 |
| AMEX60DDU001034450 | AMEX60DDU001034450 |
| AMEX60DD042100 | LOC104579117[nr]\|GZMA[hs] |
| AMEX60DD001032 | DR999_PMT12787[nr] |

| | |
| --- | --- |
| AMEX60DD040056 | LOC115819618[nr]\|MS4A15[hs] |
| AMEX60DD005288 | LRP4 |
| AMEX60DDU001017893 | AMEX60DDU001017893 |
| AMEX60DD040583 | COL22A1[nr] |
| AMEX60DDU001040972 | PIGA |
| AMEX60DDU001005786 | AMEX60DDU001005786 |
| AMEX60DDU001041222 | LOC102570572[nr]\|POPDC3[hs] |
| AMEX60DD050043 | TPP1 |
| AMEX60DD051902 | SLC29A3 |
| AMEX60DD034558 | WDR27[nr] |
| AMEX60DD051198 | NOC2L |
| AMEX60DDU001015319 | LOC114595149[nr] |
| AMEX60DD034535 | PSEN2 |
| AMEX60DDU001005139 | L1TD1-LIKE[nr] |
| AMEX60DDU001023036 | AMEX60DDU001023036 |
| AMEX60DD038570 | ALDH5A1[nr] |
| AMEX60DD008404 | WASHC3 |
| AMEX60DD004796 | AMEX60DD004796 |
| AMEX60DD019673 | BEND5 |
| AMEX60DD016102 | AMEX60DD016102 |
| AMEX60DD017628 | AMEX60DD017628 |
| AMEX60DD017683 | AMEX60DD017683 |
| AMEX60DD017694 | AMEX60DD017694 |
| AMEX60DD033956 | LOC115089681[nr] |
| AMEX60DD023807 | CADPS |
| AMEX60DD036663 | ZNF432[nr]\|ZNF268[hs] |
| AMEX60DDU001020443 | AMEX60DDU001020443 |
| AMEX60DDU001042125 | AMEX60DDU001042125 |
| AMEX60DD032287 | ZFP987[nr]\|ZNF84[hs] |
| AMEX60DD000156 | AMEX60DD000156 |
| AMEX60DD000153 | TXNRD2 |
| AMEX60DD008582 | LOC114789697[nr]\|ZFP2[hs] |
| AMEX60DDU001011308 | LOC108262910[nr]\|ERV3-2[hs] |
| AMEX60DD001263 | VAMP5[nr] |
| AMEX60DDU001005214 | AMEX60DDU001005214 |
| AMEX60DD003598 | USP8 |
| AMEX60DD008854 | OLFML3 |
| AMEX60DD014108 | ROHU_007131[nr] |
| AMEX60DD038759 | ADCY2 |
| AMEX60DD014143 | KXD1 |
| AMEX60DDU001015923 | CR1-3[nr] |
| AMEX60DD012243 | MBIP |
| AMEX60DDU001012520 | LOC115084588[nr] |
| AMEX60DDU001039630 | LOC115384260[nr] |
| AMEX60DD022612 | PIK3R4 |

| | |
|---|---|
| AMEX60DDU001036043 | AMEX60DDU001036043 |
| AMEX60DD050348 | LOC115097264[nr]\|TOR1B[hs] |
| AMEX60DDU001009822 | AMEX60DDU001009822 |
| AMEX60DD022545 | AMEX60DD022545 |
| AMEX60DD050993 | AMEX60DD050993 |
| AMEX60DD010456 | LOC115078055[nr]\|TRIM39[hs] |
| AMEX60DD026840 | LOC102349931[nr] |
| AMEX60DDU001038561 | LOC107575093[nr] |
| AMEX60DDU001008383 | AMEX60DDU001008383 |
| AMEX60DDU001008260 | AMEX60DDU001008260 |
| AMEX60DDU001019204 | AMEX60DDU001019204 |
| AMEX60DD014268 | CHAF1A |
| AMEX60DD044839 | AMEX60DD044839 |
| AMEX60DD002004 | EOD39_7673[nr]\|CAB39[hs] |
| AMEX60DD052772 | ALDH18A1 |
| AMEX60DD006793 | NRIP2[nr]\|NRIP3[hs] |
| AMEX60DD023419 | AMEX60DD023419 |
| AMEX60DDU001016711 | AMEX60DDU001016711 |
| AMEX60DD054904 | AB205_0198320[nr]\|HIC1[hs] |
| AMEX60DD010506 | AMEX60DD010506 |
| AMEX60DD019859 | D9C73_028124[nr] |
| AMEX60DD010032 | AMEX60DD010032 |
| AMEX60DD018002 | ZNF569[hs] |
| AMEX60DD029273 | TOMM22 |
| AMEX60DD000134 | CDC45 |
| AMEX60DD013569 | AMEX60DD013569 |
| AMEX60DD045914 | PPP2R2C |
| AMEX60DD038092 | RALA |
| AMEX60DD020572 | LOC115076055[nr]\|ABCC1[hs] |
| AMEX60DDU001034175 | LOC115469110[nr]\|HARBI1[hs] |
| AMEX60DDU001024190 | AMEX60DDU001024190 |
| AMEX60DDU001017640 | LOC115396492[nr] |
| AMEX60DDU001027037 | MALRD1[nr] |
| AMEX60DDU001038960 | AMEX60DDU001038960 |
| AMEX60DD000551 | AMEX60DD000551 |
| AMEX60DD047987 | LOC108792595[nr]\|SEPTIN10[hs] |
| AMEX60DD019006 | AMEX60DD019006 |
| AMEX60DD031325 | AMEX60DD031325 |
| AMEX60DDU001032975 | AMEX60DDU001032975 |
| AMEX60DD028073 | PPIL3.S[nr]\|PPIL3[hs] |
| AMEX60DDU001008691 | XELAEV_18008412MG[nr] |
| AMEX60DD001973 | AMEX60DD001973 |
| AMEX60DDU001031776 | AMEX60DDU001031776 |
| AMEX60DD014557 | MRPS22 |
| AMEX60DD003326 | AMEX60DD003326 |

| | |
| --- | --- |
| AMEX60DD048631 | AMEX60DD048631 |
| AMEX60DD007276 | NUDT8 |
| AMEX60DD051853 | AMEX60DD051853 |
| AMEX60DDU001029332 | AMEX60DDU001029332 |
| AMEX60DD010799 | CUTA |
| AMEX60DDU001038410 | TAX1BP1 |
| AMEX60DD040226 | AMEX60DD040226 |
| AMEX60DD013698 | SHC2 |
| AMEX60DD041696 | GNPNAT1 |
| AMEX60DD025855 | RAC1[nr] |
| AMEX60DD028643 | AMEX60DD028643 |
| AMEX60DDU001034297 | AMEX60DDU001034297 |
| AMEX60DD032237 | DPX16_22664[nr]\|RTL1[hs] |
| AMEX60DD025120 | GAL3ST3 |
| AMEX60DDU001026176 | LOC102461666[nr] |
| AMEX60DDU001036370 | EI555_009447[nr] |
| AMEX60DDU001040345 | AMEX60DDU001040345 |
| AMEX60DD045847 | AMEX60DD045847 |
| AMEX60DDU001026758 | AMEX60DDU001026758 |
| AMEX60DDU001003199 | AMEX60DDU001003199 |
| AMEX60DD008387 | LOC108802774[nr]\|ZNF551[hs] |
| AMEX60DD042526 | CCNH |
| AMEX60DDU001012070 | AMEX60DDU001012070 |
| AMEX60DDU001019205 | AMEX60DDU001019205 |
| AMEX60DDU001015113 | AMEX60DDU001015113 |
| AMEX60DDU001018540 | AMEX60DDU001018540 |
| AMEX60DD016754 | AMEX60DD016754 |
| AMEX60DD022818 | PLEKHA8 |
| AMEX60DD035868 | NRXN1 |
| AMEX60DDU001040495 | AMEX60DDU001040495 |
| AMEX60DD035619 | SYS1 |
| AMEX60DDU001036847 | AB205_0017970[nr]\|LOC340211[hs] |
| AMEX60DD011958 | H4C1[hs] |
| AMEX60DD037971 | TRANK1 |
| AMEX60DD021356 | LOC115084076[nr]\|SCN5A[hs] |
| AMEX60DDU001031637 | AMEX60DDU001031637 |
| AMEX60DDU001020100 | AMEX60DDU001020100 |
| AMEX60DD026790 | NECAP1 |
| AMEX60DD023392 | PODXL2 |
| AMEX60DDU001008804 | AMEX60DDU001008804 |
| AMEX60DDU001028192 | AMEX60DDU001028192 |
| AMEX60DD029228 | RPS19BP1 |
| AMEX60DD043077 | GAS1 |
| AMEX60DDU001040017 | AMEX60DDU001040017 |
| AMEX60DDU001039179 | AMEX60DDU001039179 |

| | |
|---|---|
| AMEX60DD005457 | LAPTM5 |
| AMEX60DD031487 | NPB |
| AMEX60DDU001016994 | LOC115108788[nr] |
| AMEX60DD019295 | LOC102929332[nr]\|MCCC2[hs] |
| AMEX60DD049307 | CDK8 |
| AMEX60DDU001014802 | ASPDH[nr] |
| AMEX60DD009724 | PARPI_0021074[nr]\|DCAF7[hs] |
| AMEX60DD025438 | LOC115462080[nr]\|PRDM9[hs] |
| AMEX60DD046615 | LOC101945713[nr]\|ZNF420[hs] |
| AMEX60DD014011 | EPS15L1 |
| AMEX60DD056657 | LOC114789697[nr] |
| AMEX60DD050731 | SARDH[hs] |
| AMEX60DD056331 | AMEX60DD056331 |
| AMEX60DDU001039889 | AMEX60DDU001039889 |
| AMEX60DD018360 | PRRC2C |
| AMEX60DD014163 | LOC112547415[nr] |
| AMEX60DD045371 | AMEX60DD045371 |
| AMEX60DDU001000712 | AMEX60DDU001000712 |
| AMEX60DD026780 | CLSTN3 |
| AMEX60DD053485 | AMEX60DD053485 |
| AMEX60DD006338 | PNPLA8 |
| AMEX60DDU001028098 | AMEX60DDU001028098 |
| AMEX60DDU001019496 | AMEX60DDU001019496 |
| AMEX60DDU001000888 | LOC115078619[nr]\|VPS72[hs] |
| AMEX60DDU001000562 | LOC106702552[nr] |
| AMEX60DD055290 | IGF2BP2 |
| AMEX60DD052214 | DLG5 |
| AMEX60DDU001038119 | AMEX60DDU001038119 |
| AMEX60DD035347 | AMEX60DD035347 |
| AMEX60DDU001001153 | SORD |
| AMEX60DD034922 | LOC115396500[nr] |
| AMEX60DDU001032618 | AMEX60DDU001032618 |
| AMEX60DDU001016177 | AMEX60DDU001016177 |
| AMEX60DDU001034285 | AMEX60DDU001034285 |
| AMEX60DD035068 | PYGB[nr] |
| AMEX60DD019427 | LOC101939779[nr]\|CYP2J2[hs] |
| AMEX60DDU001019915 | EOD39_8102[nr] |
| AMEX60DDU001023308 | AMEX60DDU001023308 |
| AMEX60DD024875 | PARPI_0006817[nr] |
| AMEX60DDU001036797 | AMEX60DDU001036797 |
| AMEX60DD013378 | AMEX60DD013378 |
| AMEX60DDU001018918 | AMEX60DDU001018918 |
| AMEX60DDU001016542 | TMEM39B |
| AMEX60DD030064 | LARP1 |
| AMEX60DDU001027996 | PARPI_0014716[nr] |

| | |
|---|---|
| AMEX60DDU001036359 | AMEX60DDU001036359 |
| AMEX60DDU001029653 | AMEX60DDU001029653 |
| AMEX60DD039606 | DSG2 |
| AMEX60DD010314 | GRB7 |
| AMEX60DDU001024321 | AMEX60DDU001024321 |
| AMEX60DD040129 | COPA |
| AMEX60DDU001041859 | AMEX60DDU001041859 |
| AMEX60DD002568 | LOC115092705[nr]\|GRK5[hs] |
| AMEX60DD028536 | LOC100478200[nr]\|RBM12[hs] |
| AMEX60DDU001006569 | LOC106527161[nr] |
| AMEX60DDU001011995 | AMEX60DDU001011995 |
| AMEX60DDU001029119 | LOC109200410[nr]\|LOC105373926[hs] |
| AMEX60DD054697 | AMEX60DD054697 |
| AMEX60DDU001002988 | NEMF.L[nr]\|NEMF[hs] |
| AMEX60DDU001025909 | LOC113409400[nr]\|LOC112267992[hs] |
| AMEX60DDU001030904 | AMEX60DDU001030904 |
| AMEX60DDU001001592 | AMEX60DDU001001592 |
| AMEX60DD045667 | AMEX60DD045667 |
| AMEX60DDU001018846 | AMEX60DDU001018846 |
| AMEX60DD040968 | AMEX60DD040968 |
| AMEX60DDU001038707 | AMEX60DDU001038707 |
| AMEX60DDU001008726 | AMEX60DDU001008726 |
| AMEX60DD016271 | FUZ |
| AMEX60DD033394 | AB205_0027300[nr]\|CLN8[hs] |
| AMEX60DDU001007008 | LOC114772546[nr] |
| AMEX60DDU001007944 | AMEX60DDU001007944 |
| AMEX60DD031530 | LOC115458147[nr]\|ZNF300[hs] |
| AMEX60DDU001021017 | LOC106536906[nr] |
| AMEX60DD000398 | URAD[nr] |
| AMEX60DD055967 | AMEX60DD055967 |
| AMEX60DD034958 | ARID1B |
| AMEX60DD007083 | LOC102943243[nr] |
| AMEX60DDU001039564 | AMEX60DDU001039564 |
| AMEX60DDU001015247 | CCDC57[nr] |
| AMEX60DD048359 | TBC1D23[hs] |
| AMEX60DDU001023270 | AMEX60DDU001023270 |
| AMEX60DD010580 | AMEX60DD010580 |
| AMEX60DD054915 | OVCA2 |
| AMEX60DDU001028907 | LOC108698892[nr] |
| AMEX60DD040154 | AMEX60DD040154 |
| AMEX60DDU001031726 | AMEX60DDU001031726 |
| AMEX60DD048164 | ITGBL1 |
| AMEX60DDU001030761 | AMEX60DDU001030761 |
| AMEX60DDU001017038 | AMEX60DDU001017038 |
| AMEX60DD040295 | AB205_0218780[nr]\|EIF3E[hs] |

| | |
| --- | --- |
| AMEX60DDU001034738 | AMEX60DDU001034738 |
| AMEX60DD053146 | VTI1A |
| AMEX60DDU001034103 | AMEX60DDU001034103 |
| AMEX60DDU001004751 | UCHL5 |
| AMEX60DDU001036771 | AMEX60DDU001036771 |
| AMEX60DD043088 | AMEX60DD043088 |
| AMEX60DDU001024238 | LOC112547415[nr] |
| AMEX60DDU001026561 | AMEX60DDU001026561 |
| AMEX60DDU001037790 | DPX16_22896[nr] |
| AMEX60DD028420 | CLN3 |
| AMEX60DDU001007780 | AMEX60DDU001007780 |
| AMEX60DD037469 | MMGT1 |
| AMEX60DD012921 | ACAP1[nr]\|ACAP2[hs] |
| AMEX60DD019364 | CACHD1 |
| AMEX60DD026200 | ND4L[nr] |
| AMEX60DDU001004576 | AMEX60DDU001004576 |
| AMEX60DD012369 | LOC114789697[nr]\|PRDM9[hs] |
| AMEX60DD015662 | AMEX60DD015662 |
| AMEX60DDU001016663 | CTNND1[nr] |
| AMEX60DDU001034578 | AMEX60DDU001034578 |
| AMEX60DDU001017171 | AMEX60DDU001017171 |
| AMEX60DDU001000179 | AMEX60DDU001000179 |
| AMEX60DDU001011021 | LOC106702022[nr]\|ENV[hs] |
| AMEX60DD025652 | OTUD5 |
| AMEX60DD021509 | MRPL28.L[nr] |
| AMEX60DD025955 | RAI1 |
| AMEX60DD002621 | GIGYF2 |
| AMEX60DD019881 | LOC110402634[nr]\|HECTD3[hs] |
| AMEX60DD032743 | DNAJC27 |
| AMEX60DD010909 | PSMB8[nr] |
| AMEX60DD031920 | GET3.L[nr]\|GET3[hs] |
| AMEX60DDU001014220 | AMEX60DDU001014220 |
| AMEX60DD032407 | AMEX60DD032407 |
| AMEX60DD043755 | AMEX60DD043755 |
| AMEX60DD009508 | JPH4 |
| AMEX60DD042183 | PDE4D |
| AMEX60DDU001027143 | AMEX60DDU001027143 |
| AMEX60DD039308 | AMEX60DD039308 |
| AMEX60DDU001026975 | AMEX60DDU001026975 |
| AMEX60DDU001039858 | AMEX60DDU001039858 |
| AMEX60DD029482 | CBX5 |
| AMEX60DDU001006643 | CLINT1 |
| AMEX60DDU001009520 | UPF2 |
| AMEX60DDU001005736 | UY3_18302[nr] |
| AMEX60DD033053 | AMEX60DD033053 |

| | |
|---|---|
| AMEX60DD034197 | AMEX60DD034197 |
| AMEX60DDU001033032 | LOC112546540[nr] |
| AMEX60DDU001015292 | AMEX60DDU001015292 |
| AMEX60DDU001017941 | AMEX60DDU001017941 |
| AMEX60DDU001006253 | AMEX60DDU001006253 |
| AMEX60DDU001036397 | AMEX60DDU001036397 |
| AMEX60DDU001036076 | AMEX60DDU001036076 |
| AMEX60DDU001033881 | UY3_00202[nr] |
| AMEX60DD049677 | ANKRD42 |
| AMEX60DD050914 | EDF1 |
| AMEX60DD009907 | ANAPL_03341[nr] |
| AMEX60DDU001003559 | AMEX60DDU001003559 |
| AMEX60DD034735 | TPD52L1 |
| AMEX60DDU001011777 | AMEX60DDU001011777 |
| AMEX60DDU001007018 | DPX16_12726[nr] |
| AMEX60DDU001010716 | AMEX60DDU001010716 |
| AMEX60DD023505 | LOC115091272[nr]\|EFCAB12[hs] |
| AMEX60DD020481 | IBA57[nr] |
| AMEX60DDU001020220 | IBA57[nr] |
| AMEX60DD042121 | MTREX |
| AMEX60DDU001042037 | AMEX60DDU001042037 |
| AMEX60DD008937 | ATP5PB |
| AMEX60DD050673 | AMEX60DD050673 |
| AMEX60DDU001019567 | AMEX60DDU001019567 |
| AMEX60DD052413 | AMEX60DD052413 |
| AMEX60DD032109 | LOC103056539[nr]\|TUBB4B[hs] |
| AMEX60DDU001015721 | ROHU_007131[nr] |
| AMEX60DD051453 | ICMT |
| AMEX60DDU001001611 | TAF1C[nr] |
| AMEX60DD018120 | AMEX60DD018120 |
| AMEX60DD010569 | AMEX60DD010569 |
| AMEX60DDU001018554 | AMEX60DDU001018554 |
| AMEX60DD028335 | INO80E |
| AMEX60DD035511 | SMIM28[hs] |
| AMEX60DDU001011510 | LOC106527161[nr] |
| AMEX60DD029783 | AMEX60DD029783 |
| AMEX60DD001315 | OGDH |
| AMEX60DD041942 | RICTOR |
| AMEX60DD050909 | AMEX60DD050909 |
| AMEX60DD045468 | MICU3 |
| AMEX60DDU001024301 | NAP1L1.S[nr] |
| AMEX60DDU001002700 | FQN60_016711[nr]\|LOC340211[hs] |
| AMEX60DDU001029905 | LOC114430585[nr]\|ENV[hs] |
| AMEX60DDU001013657 | CNIH4 |
| AMEX60DD003615 | LOC115459802[nr]\|NMRK2[hs] |

| | |
|---|---|
| AMEX60DD010874 | AMEX60DD010874 |
| AMEX60DD010881 | AMEX60DD010881 |
| AMEX60DD029236 | AMEX60DD029236 |
| AMEX60DDU001019197 | PLA2G12B |
| AMEX60DD050242 | LOC115251112[nr]\|ST6GALNAC4[hs] |
| AMEX60DD046359 | AMEX60DD046359 |
| AMEX60DD039857 | AMEX60DD039857 |
| AMEX60DD021230 | PSMG3 |
| AMEX60DD021659 | WDR60 |
| AMEX60DDU001033326 | AMEX60DDU001033326 |
| AMEX60DD018142 | LOC114667284[nr]\|APOA4[hs] |
| AMEX60DDU001010139 | AMEX60DDU001010139 |
| AMEX60DD014379 | LOC102461666[nr] |
| AMEX60DD028343 | LOC114590001[nr]\|NME1[hs] |
| AMEX60DDU001001500 | AMEX60DDU001001500 |
| AMEX60DD018211 | LOC101937948[nr] |
| AMEX60DD011070 | ADSS[nr]\|ADSS1[hs] |
| AMEX60DDU001040492 | AMEX60DDU001040492 |
| AMEX60DD020344 | CAPN15 |
| AMEX60DD048307 | AMEX60DD048307 |
| AMEX60DDU001004098 | VDAC3[nr]\|VDAC1[hs] |
| AMEX60DD052638 | AMEX60DD052638 |
| AMEX60DD034208 | AMEX60DD034208 |
| AMEX60DDU001000914 | LOC112547415[nr] |
| AMEX60DD031587 | D4764_03G0002610[nr] |
| AMEX60DD016648 | LOC109141055[nr]\|ERVFC1[hs] |
| AMEX60DD040987 | AMEX60DD040987 |
| AMEX60DD036222 | LBH.S[nr]\|LBH[hs] |
| AMEX60DDU001001022 | LOC105357518[nr] |
| AMEX60DDU001002563 | AMEX60DDU001002563 |
| AMEX60DD036314 | TRMT61B[nr] |
| AMEX60DDU001001355 | AMEX60DDU001001355 |
| AMEX60DDU001029638 | AMEX60DDU001029638 |
| AMEX60DDU001032192 | LOC106732794[nr] |
| AMEX60DDU001004572 | AMEX60DDU001004572 |
| AMEX60DDU001015802 | LOC114552212[nr] |
| AMEX60DD026183 | LOC113076364[nr]\|ASIC1[hs] |
| AMEX60DD019400 | KANK4 |
| AMEX60DDU001016468 | AMEX60DDU001016468 |
| AMEX60DDU001016882 | AMEX60DDU001016882 |
| AMEX60DDU001020713 | AMEX60DDU001020713 |
| AMEX60DD056450 | LOC104287732[nr]\|ZNF268[hs] |
| AMEX60DD001355 | YKT6 |
| AMEX60DDU001014246 | AMEX60DDU001014246 |
| AMEX60DD004035 | TPM1 |

| | |
|---|---|
| AMEX60DD039878 | NCOA2 |
| AMEX60DDU001013085 | AMEX60DDU001013085 |
| AMEX60DD007920 | LOC108790469[nr]\|RABL2A[hs] |
| AMEX60DDU001032822 | AMEX60DDU001032822 |
| AMEX60DDU001035848 | AMEX60DDU001035848 |
| AMEX60DD003299 | AMEX60DD003299 |
| AMEX60DD050724 | PHYPO_G00065370[nr]\|BRD3[hs] |
| AMEX60DD020430 | ANTKMT[nr] |
| AMEX60DDU001001228 | AMEX60DDU001001228 |
| AMEX60DD045876 | TMEM128 |
| AMEX60DDU001018984 | PARPI_0013120[nr] |
| AMEX60DD046501 | AMEX60DD046501 |
| AMEX60DD025070 | LOC114162038[nr] |
| AMEX60DDU001027560 | AMEX60DDU001027560 |
| AMEX60DDU001005080 | AMEX60DDU001005080 |
| AMEX60DDU001031208 | LOC114909175[nr] |
| AMEX60DDU001006315 | AMEX60DDU001006315 |
| AMEX60DD035250 | AMEX60DD035250 |
| AMEX60DD003933 | AMEX60DD003933 |
| AMEX60DD001217 | NCAPH |
| AMEX60DD030989 | LUC7L3 |
| AMEX60DD043861 | AMEX60DD043861 |
| AMEX60DDU001022350 | AMEX60DDU001022350 |
| AMEX60DD010052 | RAB5C |
| AMEX60DD025827 | AMEX60DD025827 |
| AMEX60DD000670 | TCTN1 |
| AMEX60DDU001009983 | AMEX60DDU001009983 |
| AMEX60DDU001003313 | AMEX60DDU001003313 |
| AMEX60DD027558 | PTGIS |
| AMEX60DDU001011145 | D9C73_028124[nr] |
| AMEX60DDU001005640 | AMEX60DDU001005640 |
| AMEX60DD009310 | AMEX60DD009310 |
| AMEX60DDU001026412 | AMEX60DDU001026412 |
| AMEX60DD047874 | COL4A2 |
| AMEX60DDU001038096 | AMEX60DDU001038096 |
| AMEX60DD036661 | LOC105755997[nr]\|ZNF432[hs] |
| AMEX60DDU001002048 | AMEX60DDU001002048 |
| AMEX60DD033145 | VSNL1 |
| AMEX60DDU001020958 | LOC108262910[nr] |
| AMEX60DDU001040158 | AMEX60DDU001040158 |
| AMEX60DD022399 | SLC39A12 |
| AMEX60DDU001007814 | AMEX60DDU001007814 |
| AMEX60DD012000 | AMEX60DD012000 |
| AMEX60DDU001010622 | AMEX60DDU001010622 |
| AMEX60DD053037 | CFAP58 |

| | |
|---|---|
| AMEX60DDU001015262 | AMEX60DDU001015262 |
| AMEX60DD009969 | ABI3 |
| AMEX60DD035810 | AMEX60DD035810 |
| AMEX60DDU001037347 | AMEX60DDU001037347 |
| AMEX60DDU001021167 | AMEX60DDU001021167 |
| AMEX60DDU001017605 | LOC102461666[nr] |
| AMEX60DD001504 | AMEX60DD001504 |
| AMEX60DD039214 | LOC103589677[nr]\|FLJ13839[hs] |
| AMEX60DD039325 | AMEX60DD039325 |
| AMEX60DD044054 | AMEX60DD044054 |
| AMEX60DDU001001000 | ROHU_017166[nr] |
| AMEX60DD038011 | AVL9 |
| AMEX60DD041908 | SKP2 |
| AMEX60DD021535 | HBZ[hs] |
| AMEX60DD037833 | LOC115474893[nr]\|GABRG2[hs] |
| AMEX60DD021254 | AMEX60DD021254 |
| AMEX60DD023366 | COPG1.L[nr]\|COPG1[hs] |
| AMEX60DD007408 | AMEX60DD007408 |
| AMEX60DD040926 | AMEX60DD040926 |
| AMEX60DD006641 | AMEX60DD006641 |
| AMEX60DD015785 | LOC108642978[nr] |
| AMEX60DDU001022770 | LOC102461666[nr] |
| AMEX60DD041851 | ZFR |
| AMEX60DD030226 | HDAC3 |
| AMEX60DD020291 | ADCY9 |
| AMEX60DD021557 | N/A |
| AMEX60DD035160 | CALHM4 |
| AMEX60DD005205 | SYT13 |
| AMEX60DD033240 | PDIA6 |
| AMEX60DDU001028721 | LOC115815316[nr] |
| AMEX60DDU001031765 | AMEX60DDU001031765 |
| AMEX60DDU001035704 | AMEX60DDU001035704 |
| AMEX60DDU001016186 | AMEX60DDU001016186 |
| AMEX60DD041960 | TTC33 |
| AMEX60DD021845 | H671_3G11322[nr]\|MPP7[hs] |
| AMEX60DD029590 | IGFBP6[nr]\|IGFBP5[hs] |
| AMEX60DDU001010224 | AMEX60DDU001010224 |
| AMEX60DD009217 | AMPD2 |
| AMEX60DD014023 | AMEX60DD014023 |
| AMEX60DDU001006363 | EGM_05144[nr] |
| AMEX60DDU001040599 | AMEX60DDU001040599 |
| AMEX60DDU001016217 | AMEX60DDU001016217 |
| AMEX60DDU001013016 | AMEX60DDU001013016 |
| AMEX60DD017860 | PPP2R1A |
| AMEX60DD030183 | LOC102357698[nr]\|LRTOMT[hs] |

| | |
|---|---|
| AMEX60DD037377 | AMEX60DD037377 |
| AMEX60DD019632 | LOC111196389[nr]\|LC27[hs] |
| AMEX60DDU001017885 | AMEX60DDU001017885 |
| AMEX60DD001277 | AMEX60DD001277 |
| AMEX60DD015820 | AMEX60DD015820 |
| AMEX60DD044916 | LAPTM4A |
| AMEX60DD042149 | AMEX60DD042149 |
| AMEX60DDU001005505 | N/A |
| AMEX60DDU001041685 | LOC108797154[nr] |
| AMEX60DD015771 | ILVBL |
| AMEX60DDU001016013 | D9C73_028124[nr] |
| AMEX60DD005381 | H920_00843[nr]\|PPP1R8[hs] |
| AMEX60DD007023 | AMEX60DD007023 |
| AMEX60DD006962 | PEX26 |
| AMEX60DD030157 | LOC104326893[nr]\|NPY2R[hs] |
| AMEX60DD046831 | AMEX60DD046831 |
| AMEX60DD002045 | PLS1 |
| AMEX60DDU001003083 | LOC115657053[nr]\|FIP1L1[hs] |
| AMEX60DD056030 | AMEX60DD056030 |
| AMEX60DD026351 | N306_09481[nr]\|ZNF629[hs] |
| AMEX60DD021318 | DR999_PMT13074[nr] |
| AMEX60DD049357 | LOC115092050[nr]\|IFT88[hs] |
| AMEX60DDU001027006 | AMEX60DDU001027006 |
| AMEX60DDU001000840 | LOC112546943[nr] |
| AMEX60DD032705 | LOC115467022[nr] |
| AMEX60DD054129 | DHRS11 |
| AMEX60DDU001002138 | AMEX60DDU001002138 |
| AMEX60DD024087 | ABHD14A |
| AMEX60DDU001011372 | N/A |
| AMEX60DDU001009967 | AMEX60DDU001009967 |
| AMEX60DDU001030382 | AMEX60DDU001030382 |
| AMEX60DDU001036502 | AMEX60DDU001036502 |
| AMEX60DD023657 | AMEX60DD023657 |
| AMEX60DD051333 | MORN1[nr] |
| AMEX60DDU001019092 | AMEX60DDU001019092 |
| AMEX60DDU001027860 | AMEX60DDU001027860 |
| AMEX60DD021408 | LOC115472519[nr] |
| AMEX60DD030283 | SRA1[nr] |
| AMEX60DD002319 | CEP63 |
| AMEX60DD010341 | DUI87_17252[nr] |
| AMEX60DDU001007037 | LOC102461666[nr] |
| AMEX60DDU001037977 | AMEX60DDU001037977 |
| AMEX60DD002869 | AMEX60DD002869 |
| AMEX60DDU001017286 | LOC108704594[nr] |
| AMEX60DD045328 | LOC115092775[nr]\|ADAM9[hs] |

| | |
|---|---|
| AMEX60DDU001003041 | EAF1 |
| AMEX60DDU001030630 | AMEX60DDU001030630 |
| AMEX60DD011926 | TMEM87A |
| AMEX60DD015550 | D623_10022610[nr] |
| AMEX60DDU001040829 | AMEX60DDU001040829 |
| AMEX60DDU001036198 | AMEX60DDU001036198 |
| AMEX60DDU001017331 | AMEX60DDU001017331 |
| AMEX60DDU001025571 | AMEX60DDU001025571 |
| AMEX60DD043798 | HOOK3 |
| AMEX60DD006519 | DR999_PMT05479[nr] |
| AMEX60DD025615 | MECP2[hs] |
| AMEX60DD000753 | ALKBH2 |
| AMEX60DD031464 | SLC25A10 |
| AMEX60DD048369 | ABI3BP |
| AMEX60DD004864 | SYT9[nr]\|SYT10[hs] |
| AMEX60DDU001027500 | IP6K3[nr] |
| AMEX60DD001634 | FXR1 |
| AMEX60DD002674 | UGGT1 |
| AMEX60DDU001020778 | AMEX60DDU001020778 |
| AMEX60DDU001038721 | AMEX60DDU001038721 |
| AMEX60DDU001001759 | FAM219A |
| AMEX60DD001393 | AMEX60DD001393 |
| AMEX60DD032933 | RCAN2[hs] |
| AMEX60DD018582 | LOC108713979[nr]\|LOC105373926[hs] |
| AMEX60DDU001041179 | ORF2[nr]\|LOC340211[hs] |
| AMEX60DDU001027010 | AMEX60DDU001027010 |
| AMEX60DD041289 | LOC114447088[nr] |
| AMEX60DDU001007972 | AMEX60DDU001007972 |
| AMEX60DD022248 | HEPACAM2 |
| AMEX60DD017211 | KLHL36 |
| AMEX60DD044635 | PAPSS1 |
| AMEX60DDU001010521 | AMEX60DDU001010521 |
| AMEX60DD008137 | LOC115077699[nr]\|CASR[hs] |
| AMEX60DD009265 | SDR39U1[hs] |
| AMEX60DDU001018535 | LOC112545447[nr] |
| AMEX60DDU001036273 | AMEX60DDU001036273 |
| AMEX60DD040634 | N/A |
| AMEX60DD010873 | AMEX60DD010873 |
| AMEX60DD032571 | MPV17 |
| AMEX60DD009655 | VMD2[nr] |
| AMEX60DD005143 | BRD2[nr] |
| AMEX60DD034402 | LOC107292065[nr]\|IGF2R[hs] |
| AMEX60DD050277 | GOLGA2 |
| AMEX60DDU001031668 | AMEX60DDU001031668 |
| AMEX60DD034644 | EPB41L2 |

| | |
| --- | --- |
| AMEX60DDU001013290 | AMEX60DDU001013290 |
| AMEX60DDU001029677 | AMEX60DDU001029677 |
| AMEX60DD037930 | AMEX60DD037930 |
| AMEX60DD049864 | INPPL1 |
| AMEX60DDU001038372 | AMEX60DDU001038372 |
| AMEX60DD030901 | LLAP_15491[nr]\|MIF4GD[hs] |
| AMEX60DD014581 | LMNB2 |
| AMEX60DD010653 | LOC115085847[nr]\|TRIM39[hs] |
| AMEX60DD009161 | LOC112109564[nr]\|USP49[hs] |
| AMEX60DD041230 | LOC115381268[nr] |
| AMEX60DDU001038778 | LOC112545658[nr] |
| AMEX60DDU001037296 | LOC108783928[nr] |
| AMEX60DD043833 | UY3_00210[nr]\|SHB[hs] |
| AMEX60DD045821 | TAPT1 |
| AMEX60DD026232 | AMEX60DD026232 |
| AMEX60DDU001022906 | AMEX60DDU001022906 |
| AMEX60DDU001029350 | DUT |
| AMEX60DDU001032133 | LOC102348975[nr] |
| AMEX60DD015594 | AMEX60DD015594 |
| AMEX60DD042559 | AMEX60DD042559 |
| AMEX60DDU001028352 | AMEX60DDU001028352 |
| AMEX60DDU001032601 | AMEX60DDU001032601 |
| AMEX60DD020962 | AMEX60DD020962 |
| AMEX60DD040253 | CTHRC1.L[nr]\|CTHRC1[hs] |
| AMEX60DD042204 | KIF2A |
| AMEX60DD041404 | LOC115462790[nr]\|ACSBG2[hs] |
| AMEX60DDU001028656 | LP2[nr] |
| AMEX60DD011340 | BEGAIN[nr] |
| AMEX60DDU001001105 | AMEX60DDU001001105 |
| AMEX60DD029975 | KMT2D |
| AMEX60DD042135 | AMEX60DD042135 |
| AMEX60DD047852 | CNOT11 |
| AMEX60DDU001017725 | LOC115204871[nr] |
| AMEX60DDU001001675 | AMEX60DDU001001675 |
| AMEX60DD020535 | ASZ78_006520[nr]\|CAPRIN1[hs] |
| AMEX60DD002385 | NCK1 |
| AMEX60DD043374 | DENND4C |
| AMEX60DD020659 | AMEX60DD020659 |
| AMEX60DD021527 | HBG1[hs] |
| AMEX60DDU001004645 | LOC116219103[nr] |
| AMEX60DD044757 | LOC114430585[nr] |
| AMEX60DD011322 | LOC115478131[nr]\|PKDCC[hs] |
| AMEX60DDU001034912 | LOC115087034[nr] |
| AMEX60DDU001038091 | AMEX60DDU001038091 |
| AMEX60DDU001015424 | AMEX60DDU001015424 |

| | |
|---|---|
| AMEX60DD052372 | SZRD1[hs] |
| AMEX60DDU001014548 | AMEX60DDU001014548 |
| AMEX60DD049013 | CDADC1 |
| AMEX60DD052122 | SLC45A1[nr] |
| AMEX60DD028955 | TXNDC15 |
| AMEX60DDU001026889 | AMEX60DDU001026889 |
| AMEX60DDU001014297 | AMEX60DDU001014297 |
| AMEX60DDU001034938 | DPX16_9931[nr] |
| AMEX60DD023502 | IFT122 |
| AMEX60DD031321 | BAHCC1 |
| AMEX60DDU001001815 | CA3.L[nr]\|CA3[hs] |
| AMEX60DD029720 | AMEX60DD029720 |
| AMEX60DDU001037160 | AMEX60DDU001037160 |
| AMEX60DDU001024466 | LOC106732794[nr] |
| AMEX60DD004362 | H355_010333[nr]\|KMT5B[hs] |
| AMEX60DDU001041824 | AMEX60DDU001041824 |
| AMEX60DDU001010025 | AMEX60DDU001010025 |
| AMEX60DD020127 | LOC114789635[nr]\|ZNF658[hs] |
| AMEX60DDU001023701 | AMEX60DDU001023701 |
| AMEX60DDU001013607 | AMEX60DDU001013607 |
| AMEX60DD043124 | KANK1 |
| AMEX60DDU001040589 | LOC106732742[nr] |
| AMEX60DD049899 | RHOG |
| AMEX60DD050397 | PLPP7 |
| AMEX60DD051143 | TARDBP |
| AMEX60DD003669 | RAB27A |
| AMEX60DDU001031308 | AMEX60DDU001031308 |
| AMEX60DDU001004099 | VDAC3[nr]\|VDAC1[hs] |
| AMEX60DDU001012339 | LOC112547415[nr] |
| AMEX60DD040884 | AMEX60DD040884 |
| AMEX60DDU001014840 | AMEX60DDU001014840 |
| AMEX60DDU001006661 | AMEX60DDU001006661 |
| AMEX60DD029728 | AMEX60DD029728 |
| AMEX60DDU001041116 | D9C73_028124[nr] |
| AMEX60DDU001006913 | LOC115082327[nr]\|CCAR2[hs] |
| AMEX60DDU001021779 | LOC113748120[nr] |
| AMEX60DD042947 | CDC42SE2 |
| AMEX60DD050935 | LOC114595149[nr] |
| AMEX60DD032748 | CENPO |
| AMEX60DD045910 | DR999_PMT06903[nr]\|WFS1[hs] |
| AMEX60DD009059 | AMEX60DD009059 |
| AMEX60DD000223 | PPM1F |
| AMEX60DD037700 | AMEX60DD037700 |
| AMEX60DD042205 | KIF2A |
| AMEX60DD043723 | CCNI |

| | |
| --- | --- |
| AMEX60DDU001025660 | BBIP1[nr] |
| AMEX60DD025427 | AMEX60DD025427 |
| AMEX60DD006608 | AMEX60DD006608 |
| AMEX60DD033517 | AMEX60DD033517 |
| AMEX60DD007841 | TMPO |
| AMEX60DDU001028139 | AMEX60DDU001028139 |
| AMEX60DDU001021127 | LOC109070583[nr]\|HARBI1[hs] |
| AMEX60DDU001021555 | LOC112543511[nr] |
| AMEX60DD004763 | CUNH11ORF16[nr]\|C11ORF16[hs] |
| AMEX60DD002413 | H355_016656[nr]\|CCL20[hs] |
| AMEX60DD025518 | WNK3 |
| AMEX60DDU001013797 | AMEX60DDU001013797 |
| AMEX60DDU001000430 | LOC115467692[nr]\|HARBI1[hs] |
| AMEX60DDU001010043 | LOC112547415[nr] |
| AMEX60DDU001023417 | D4764_09G0009570[nr] |
| AMEX60DD035087 | TMEM87B |
| AMEX60DD015952 | AB205_0167070[nr]\|NCAM1[hs] |
| AMEX60DD022486 | LOC115084301[nr] |
| AMEX60DD055206 | LOC104028619[nr] |
| AMEX60DD002233 | AMEX60DD002233 |
| AMEX60DD006743 | C2CD5 |
| AMEX60DD030488 | FHIT |
| AMEX60DDU001009301 | ROHU_026682[nr] |
| AMEX60DD024774 | AMEX60DD024774 |
| AMEX60DD041416 | AMEX60DD041416 |
| AMEX60DD053363 | ASZ78_003287[nr]\|CHST15[hs] |
| AMEX60DD044253 | SLC9B2 |
| AMEX60DD027924 | CTBP2L.L[nr]\|CTBP2[hs] |
| AMEX60DD009230 | AMEX60DD009230 |
| AMEX60DD044661 | CXXC4[nr] |
| AMEX60DDU001009088 | AMEX60DDU001009088 |
| AMEX60DD049665 | DLG2 |
| AMEX60DD006939 | LOC113746826[nr]\|RTL1[hs] |
| AMEX60DDU001007492 | GABARAPL2.L[nr]\|GABARAPL2[hs] |
| AMEX60DDU001013450 | AMEX60DDU001013450 |
| AMEX60DD006548 | MTERF2 |
| AMEX60DDU001035612 | AMEX60DDU001035612 |
| AMEX60DDU001027400 | AMEX60DDU001027400 |
| AMEX60DD036485 | LOC111609900[nr] |
| AMEX60DD010165 | AMEX60DD010165 |
| AMEX60DD022658 | LOC107982656[nr] |
| AMEX60DDU001027793 | AMEX60DDU001027793 |
| AMEX60DDU001030185 | LOC108718530[nr] |
| AMEX60DDU001042025 | AMEX60DDU001042025 |
| AMEX60DD011854 | MNAT1 |

| | |
|---|---|
| AMEX60DDU001002039 | PFDN2 |
| AMEX60DD011904 | CHP1 |
| AMEX60DD022863 | MPP1 |
| AMEX60DDU001020868 | AMEX60DDU001020868 |
| AMEX60DDU001036619 | AMEX60DDU001036619 |
| AMEX60DD013912 | AMEX60DD013912 |
| AMEX60DDU001010088 | AMEX60DDU001010088 |
| AMEX60DD005612 | SYTL1 |
| AMEX60DD030303 | CCT3 |
| AMEX60DD018740 | AMEX60DD018740 |
| AMEX60DD048183 | CLYBL[nr] |
| AMEX60DD029447 | AMEX60DD029447 |
| AMEX60DD029619 | LETMD1[nr] |
| AMEX60DD032497 | AMEX60DD032497 |
| AMEX60DD000058 | LOC115474470[nr]\|ZNF268[hs] |
| AMEX60DDU001026477 | AMEX60DDU001026477 |
| AMEX60DDU001023625 | LOC108698892[nr]\|NYNRIN[hs] |
| AMEX60DD006497 | DNM1L |
| AMEX60DD031174 | GNA13 |
| AMEX60DDU001000663 | LOC100491442[nr] |
| AMEX60DD016904 | E1301_TTI013651[nr] |
| AMEX60DDU001003423 | AMEX60DDU001003423 |
| AMEX60DD004546 | CD81 |
| AMEX60DDU001026203 | AMEX60DDU001026203 |
| AMEX60DD004390 | AMEX60DD004390 |
| AMEX60DD043653 | MFHAS1.L[nr]\|MFHAS1[hs] |
| AMEX60DD027986 | MYLPF |
| AMEX60DD001912 | P2RY12 |
| AMEX60DDU001003127 | AMEX60DDU001003127 |
| AMEX60DD007422 | IQUB |
| AMEX60DD020620 | KNOP1 |
| AMEX60DD003323 | LOC106591837[nr] |
| AMEX60DD016761 | BCO1 |
| AMEX60DD007018 | CREB3L2 |
| AMEX60DDU001031137 | LOC112547415[nr] |
| AMEX60DD017083 | RPL13 |
| AMEX60DDU001039541 | UQCRC1.L[nr]\|UQCRC1[hs] |
| AMEX60DD004418 | SLC25A22 |
| AMEX60DDU001027534 | AMEX60DDU001027534 |
| AMEX60DD022327 | LOC115084289[nr]\|MIOS[hs] |
| AMEX60DDU001017463 | LOC108710362[nr] |
| AMEX60DDU001019897 | AMEX60DDU001019897 |
| AMEX60DD025636 | ATP6AP1.2.S[nr]\|ATP6AP1[hs] |
| AMEX60DDU001001325 | AMEX60DDU001001325 |
| AMEX60DD026009 | LOC115083832[nr]\|ZKSCAN8[hs] |

| | |
| --- | --- |
| AMEX60DD048437 | RIOX2 |
| AMEX60DD025485 | AMEX60DD025485 |
| AMEX60DDU001024789 | AMEX60DDU001024789 |
| AMEX60DDU001004321 | AMEX60DDU001004321 |
| AMEX60DDU001001179 | LOC115458066[nr]\|DUOX2[hs] |
| AMEX60DD020843 | AMEX60DD020843 |
| AMEX60DD054214 | AUTS2 |
| AMEX60DD019305 | AMEX60DD019305 |
| AMEX60DD050224 | LOC114789635[nr]\|ZNF160[hs] |
| AMEX60DD053420 | CASZ1 |
| AMEX60DD030780 | AMEX60DD030780 |
| AMEX60DDU001017530 | AMEX60DDU001017530 |
| AMEX60DDU001026277 | AMEX60DDU001026277 |
| AMEX60DDU001015246 | AMEX60DDU001015246 |
| AMEX60DD040920 | AMEX60DD040920 |
| AMEX60DD021127 | LOC108700307[nr] |
| AMEX60DDU001008377 | AMEX60DDU001008377 |
| AMEX60DD054225 | NSUN5 |
| AMEX60DDU001007256 | AMEX60DDU001007256 |
| AMEX60DDU001025441 | AMEX60DDU001025441 |
| AMEX60DD009320 | AMEX60DD009320 |
| AMEX60DDU001003940 | AMEX60DDU001003940 |
| AMEX60DD025059 | CFL2[nr] |
| AMEX60DD038170 | AMEX60DD038170 |
| AMEX60DD026540 | LOC115077933[nr] |
| AMEX60DDU001030177 | AMEX60DDU001030177 |
| AMEX60DDU001026883 | AMEX60DDU001026883 |
| AMEX60DDU001008083 | AMEX60DDU001008083 |
| AMEX60DD042419 | BTF3.S[nr]\|BTF3[hs] |
| AMEX60DD027493 | AMEX60DD027493 |
| AMEX60DDU001013480 | LOC115400030[nr] |
| AMEX60DD041190 | LOC101526436[nr]\|ZNF510[hs] |
| AMEX60DDU001006533 | LOC102461666[nr] |
| AMEX60DDU001008661 | AMEX60DDU001008661 |
| AMEX60DDU001013514 | LOC102450277[nr] |
| AMEX60DD024698 | LOC115480055[nr]\|WDR62[hs] |
| AMEX60DD031425 | GAA |
| AMEX60DDU001011425 | LOC115426258[nr]\|HARBI1[hs] |
| AMEX60DD011577 | E2I00_012472[nr]\|TOGARAM1[hs] |
| AMEX60DD021404 | AMEX60DD021404 |
| AMEX60DDU001019840 | DUT |
| AMEX60DD031910 | DHPS |
| AMEX60DD044659 | PPA2 |
| AMEX60DD049841 | LOC102455075[nr]\|ARRB1[hs] |
| AMEX60DDU001010409 | AMEX60DDU001010409 |

| | |
|---|---|
| AMEX60DD050641 | KCNT1 |
| AMEX60DD011453 | AREL1 |
| AMEX60DDU001029124 | AMEX60DDU001029124 |
| AMEX60DD025344 | LOC111947684[nr] |
| AMEX60DD051588 | AMEX60DD051588 |
| AMEX60DD020879 | GRID2IP |
| AMEX60DD053636 | FAM118B |
| AMEX60DD003878 | BBS4[nr] |
| AMEX60DDU001013086 | AMEX60DDU001013086 |
| AMEX60DD050023 | LOC102378197[nr]\|NNMT[hs] |
| AMEX60DDU001038129 | AMEX60DDU001038129 |
| AMEX60DD022136 | AMEX60DD022136 |
| AMEX60DDU001004085 | AMEX60DDU001004085 |
| AMEX60DDU001032857 | AMEX60DDU001032857 |
| AMEX60DDU001033981 | AMEX60DDU001033981 |
| AMEX60DDU001015710 | AMEX60DDU001015710 |
| AMEX60DDU001035868 | AMEX60DDU001035868 |
| AMEX60DDU001012506 | AMEX60DDU001012506 |
| AMEX60DD051621 | FBXL15 |
| AMEX60DD023376 | LOC100486992[nr] |
| AMEX60DDU001027042 | AMEX60DDU001027042 |
| AMEX60DDU001030932 | AMEX60DDU001030932 |
| AMEX60DDU001012990 | AMEX60DDU001012990 |
| AMEX60DD017437 | AMEX60DD017437 |
| AMEX60DD010679 | LOC106592826[nr] |
| AMEX60DDU001013788 | AMEX60DDU001013788 |
| AMEX60DDU001039133 | AMEX60DDU001039133 |
| AMEX60DDU001016819 | LOC115006618[nr] |
| AMEX60DD045305 | AMEX60DD045305 |
| AMEX60DDU001018379 | AMEX60DDU001018379 |
| AMEX60DDU001041090 | AMEX60DDU001041090 |
| AMEX60DD038687 | NDUFS6 |
| AMEX60DDU001035118 | AMEX60DDU001035118 |
| AMEX60DD008933 | EOD39_5762[nr] |
| AMEX60DD035513 | HEBP2[nr] |
| AMEX60DDU001017652 | AMEX60DDU001017652 |
| AMEX60DD048662 | STK24 |
| AMEX60DDU001038132 | AMEX60DDU001038132 |
| AMEX60DDU001022871 | AMEX60DDU001022871 |
| AMEX60DDU001011167 | LOC114645960[nr] |
| AMEX60DD056644 | AMEX60DD056644 |
| AMEX60DD054502 | MYL10[nr] |
| AMEX60DD021573 | LOC101350445[nr]\|XRCC2[hs] |
| AMEX60DD026477 | LOC114645960[nr] |
| AMEX60DD019120 | LOC101944505[nr] |

| | |
|---|---|
| AMEX60DD035631 | LOC101944505[nr] |
| AMEX60DD011402 | AMEX60DD011402 |
| AMEX60DD050062 | LOC115091734[nr] |
| AMEX60DD000150 | TXNRD2[nr] |
| AMEX60DD008289 | SLC38A2[nr] |
| AMEX60DD000934 | PXMP2 |
| AMEX60DDU001003073 | LOC112547415[nr] |
| AMEX60DD053410 | LOC112850887[nr]\|ZNF12[hs] |
| AMEX60DD027263 | AMEX60DD027263 |
| AMEX60DD046503 | AMEX60DD046503 |
| AMEX60DD021423 | NAGA.L[nr]\|NAGA[hs] |
| AMEX60DD022128 | AMEX60DD022128 |
| AMEX60DDU001003018 | AMEX60DDU001003018 |
| AMEX60DD000949 | TBC1D10A |
| AMEX60DDU001018053 | LOC115147301[nr] |
| AMEX60DD013256 | AMEX60DD013256 |
| AMEX60DDU001024026 | AMEX60DDU001024026 |
| AMEX60DD055655 | GORASP2 |
| AMEX60DDU001032312 | SETD7[nr] |
| AMEX60DD024414 | NAPA |
| AMEX60DD012564 | AMEX60DD012564 |
| AMEX60DD000503 | AMEX60DD000503 |
| AMEX60DD045452 | AMEX60DD045452 |
| AMEX60DD003465 | AMEX60DD003465 |
| AMEX60DDU001024167 | AMEX60DDU001024167 |
| AMEX60DDU001014226 | AMEX60DDU001014226 |
| AMEX60DD002913 | AMEX60DD002913 |
| AMEX60DD016171 | LOC108696938[nr]\|DYRK1A[hs] |
| AMEX60DDU001007136 | AMEX60DDU001007136 |
| AMEX60DD004983 | AMEX60DD004983 |
| AMEX60DDU001006521 | LOC115396492[nr] |
| AMEX60DD029985 | CCDC65[hs] |
| AMEX60DDU001007874 | AMEX60DDU001007874 |
| AMEX60DD028337 | HIRIP3 |
| AMEX60DDU001035948 | LOC115370421[nr] |
| AMEX60DD039985 | LOC115085471[nr] |
| AMEX60DDU001013867 | AMEX60DDU001013867 |
| AMEX60DD036670 | AMEX60DD036670 |
| AMEX60DDU001023426 | AMEX60DDU001023426 |
| AMEX60DD045735 | TBC1D19 |
| AMEX60DD014682 | RAB11B |
| AMEX60DDU001017356 | LOC115374818[nr] |
| AMEX60DD056118 | CLASP1 |
| AMEX60DDU001026634 | AMEX60DDU001026634 |
| AMEX60DD054250 | LOC101944505[nr] |

| | |
|---|---|
| AMEX60DDU001009572 | AMEX60DDU001009572 |
| AMEX60DD004758 | DENND2B |
| AMEX60DD044009 | PPM1K |
| AMEX60DD014911 | PI4KB |
| AMEX60DD010906 | AMEX60DD010906 |
| AMEX60DD002849 | LOC115088534[nr]\|HARBI1[hs] |
| AMEX60DDU001016320 | HNRNPA1[nr] |
| AMEX60DDU001004389 | AMEX60DDU001004389 |
| AMEX60DD031039 | LOC111565595[nr] |
| AMEX60DDU001006736 | AMEX60DDU001006736 |
| AMEX60DDU001029087 | LOC108784099[nr]\|HARBI1[hs] |
| AMEX60DD028497 | ZNF397[nr]\|ZNF420[hs] |
| AMEX60DD002407 | AMEX60DD002407 |
| AMEX60DD009620 | LOC113105364[nr]\|ERV3-2[hs] |
| AMEX60DDU001006461 | SMYD3 |
| AMEX60DDU001016388 | AMEX60DDU001016388 |
| AMEX60DD019136 | AMEX60DD019136 |
| AMEX60DD022797 | AMEX60DD022797 |
| AMEX60DD009416 | LOC102361899[nr]\|ZC3HAV1[hs] |
| AMEX60DDU001027762 | AMEX60DDU001027762 |
| AMEX60DD051514 | LOC104914172[nr] |
| AMEX60DD053588 | ARHGAP32 |
| AMEX60DDU001029606 | DPX16_21124[nr] |
| AMEX60DD050251 | FAM102A |
| AMEX60DD020149 | LOC101522182[nr]\|ZNF300[hs] |
| AMEX60DD031192 | EOD39_0090[nr]\|PRKAR1A[hs] |
| AMEX60DD005105 | PDHX |
| AMEX60DD032935 | LOC115088107[nr]\|CYP39A1[hs] |
| AMEX60DD048845 | PIBF1 |
| AMEX60DD011126 | NAA30 |
| AMEX60DDU001015690 | LOC112543511[nr] |
| AMEX60DDU001033527 | AMEX60DDU001033527 |
| AMEX60DDU001030556 | AMEX60DDU001030556 |
| AMEX60DDU001022025 | AMEX60DDU001022025 |
| AMEX60DD030236 | LOC115080011[nr]\|PCDHGA7[hs] |
| AMEX60DDU001040309 | AMEX60DDU001040309 |
| AMEX60DD046982 | QTRT2 |
| AMEX60DD055504 | USP40[nr] |
| AMEX60DD022081 | CCDC126 |
| AMEX60DD025834 | VWA3A |
| AMEX60DDU001012149 | AMEX60DDU001012149 |
| AMEX60DD042066 | AMEX60DD042066 |
| AMEX60DD035767 | SNAP25 |
| AMEX60DDU001015030 | AMEX60DDU001015030 |
| AMEX60DDU001027663 | AMEX60DDU001027663 |

| | |
|---|---|
| AMEX60DDU001025090 | GSONMT00006483001[nr] |
| AMEX60DD005296 | ARFGAP2 |
| AMEX60DD035802 | TASP1 |
| AMEX60DDU001000668 | AMEX60DDU001000668 |
| AMEX60DDU001040775 | AMEX60DDU001040775 |
| AMEX60DDU001012555 | CNGB3.L[nr] |
| AMEX60DDU001037651 | AMEX60DDU001037651 |
| AMEX60DDU001018804 | CDH1D[nr] |
| AMEX60DD039727 | LOC109975224[nr] |
| AMEX60DD008148 | PARPI_0016918[nr]\|TAF3[hs] |
| AMEX60DDU001033891 | LOC106702273[nr]\|ENV[hs] |
| AMEX60DDU001029232 | LOC106527161[nr] |
| AMEX60DD014825 | LOC113746826[nr] |
| AMEX60DD029583 | ZNF740 |
| AMEX60DD042524 | AMEX60DD042524 |
| AMEX60DD004582 | PTS[nr] |
| AMEX60DD056651 | AMEX60DD056651 |
| AMEX60DD050170 | AMEX60DD050170 |
| AMEX60DD012626 | CAMTA2[nr]\|CAMTA1[hs] |
| AMEX60DDU001022145 | AMEX60DDU001022145 |
| AMEX60DD041803 | ST8SIA3 |
| AMEX60DD032644 | LOC108804010[nr] |
| AMEX60DD032366 | GM13212[nr]\|ZNF717[hs] |
| AMEX60DDU001000907 | AMEX60DDU001000907 |
| AMEX60DD047464 | AMEX60DD047464 |
| AMEX60DDU001000619 | KIAA0586[nr] |
| AMEX60DDU001016007 | AMEX60DDU001016007 |
| AMEX60DD004176 | DR999_PMT03568[nr]\|ABHD2[hs] |
| AMEX60DD027813 | LOC115100255[nr] |
| AMEX60DD028641 | AMEX60DD028641 |
| AMEX60DD046530 | AMEX60DD046530 |
| AMEX60DDU001006695 | AMEX60DDU001006695 |
| AMEX60DD019888 | AMEX60DD019888 |
| AMEX60DDU001018610 | AMEX60DDU001018610 |
| AMEX60DDU001022922 | UY3_00081[nr] |
| AMEX60DDU001004147 | AMEX60DDU001004147 |
| AMEX60DD053189 | AMEX60DD053189 |
| AMEX60DDU001018394 | AMEX60DDU001018394 |
| AMEX60DD022577 | ROHU_012255[nr] |
| AMEX60DD046128 | THNSL2 |
| AMEX60DD029172 | TEF |
| AMEX60DD006569 | PRMT8 |
| AMEX60DDU001011101 | AMEX60DDU001011101 |
| AMEX60DD043262 | AMEX60DD043262 |
| AMEX60DD035021 | MFSD4B |

| | |
| --- | --- |
| AMEX60DDU001023795 | LOC115469623[nr] |
| AMEX60DD049439 | AMEX60DD049439 |
| AMEX60DD023332 | SLC25A20.S[nr]\|SLC25A20[hs] |
| AMEX60DD017063 | AMEX60DD017063 |
| AMEX60DD024731 | AMEX60DD024731 |
| AMEX60DD025269 | AMEX60DD025269 |
| AMEX60DDU001020724 | LOC104496527[nr]\|ANO3[hs] |
| AMEX60DD004808 | CTR9 |
| AMEX60DDU001037018 | AMEX60DDU001037018 |
| AMEX60DDU001039543 | UY3_09865[nr] |
| AMEX60DDU001035978 | AMEX60DDU001035978 |
| AMEX60DDU001032834 | AMEX60DDU001032834 |
| AMEX60DDU001024556 | LOC101944505[nr] |
| AMEX60DDU001039440 | AMEX60DDU001039440 |
| AMEX60DD048355 | LOC115080317[nr]\|ZKSCAN3[hs] |
| AMEX60DD016742 | LOC115470863[nr]\|CES2[hs] |
| AMEX60DD050248 | DPM2[nr] |
| AMEX60DD017961 | AMEX60DD017961 |
| AMEX60DDU001021522 | AMEX60DDU001021522 |
| AMEX60DD039829 | ADHFE1 |
| AMEX60DD039205 | AMEX60DD039205 |
| AMEX60DD016214 | AMEX60DD016214 |
| AMEX60DD020810 | LOC115075901[nr]\|NOXO1[hs] |
| AMEX60DDU001017950 | AMEX60DDU001017950 |
| AMEX60DDU001024951 | AMEX60DDU001024951 |
| AMEX60DD001420 | SLC23A2 |
| AMEX60DDU001016377 | AMEX60DDU001016377 |
| AMEX60DDU001040321 | AMEX60DDU001040321 |
| AMEX60DDU001035080 | PARPI_0017113[nr] |
| AMEX60DDU001027028 | AMEX60DDU001027028 |
| AMEX60DDU001016315 | AMEX60DDU001016315 |
| AMEX60DDU001003945 | AMEX60DDU001003945 |
| AMEX60DD029079 | AMEX60DD029079 |
| AMEX60DD005563 | RPL37A |
| AMEX60DD020675 | PARPI_0018479[nr]\|GPR146[hs] |
| AMEX60DD056777 | LOC102929739[nr]\|ZNF34[hs] |
| AMEX60DDU001001053 | UY3_10192[nr] |
| AMEX60DD055596 | AMEX60DD055596 |
| AMEX60DDU001024191 | LOC115088534[nr] |
| AMEX60DDU001021546 | AMEX60DDU001021546 |
| AMEX60DDU001032809 | AMEX60DDU001032809 |
| AMEX60DDU001036801 | AMEX60DDU001036801 |
| AMEX60DDU001025298 | AMEX60DDU001025298 |
| AMEX60DDU001038758 | BBIP1[nr] |
| AMEX60DD000609 | XELAEV_18000201MG[nr] |

| | |
|---|---|
| AMEX60DDU001000371 | AMEX60DDU001000371 |
| AMEX60DDU001031101 | AMEX60DDU001031101 |
| AMEX60DD055272 | LOC104867555[nr] |
| AMEX60DDU001037478 | AMEX60DDU001037478 |
| AMEX60DD021538 | HBZ[hs] |
| AMEX60DD036886 | AMEX60DD036886 |
| AMEX60DD011873 | GPR135 |
| AMEX60DDU001025653 | AMEX60DDU001025653 |
| AMEX60DDU001022592 | LOC103345346[nr] |
| AMEX60DDU001025406 | LOC114595149[nr] |
| AMEX60DDU001009681 | LOC115080906[nr] |
| AMEX60DDU001042246 | AMEX60DDU001042246 |
| AMEX60DD024222 | UBA7[nr]\|UBA1[hs] |
| AMEX60DD016477 | EPN1 |
| AMEX60DD000862 | TPST2 |
| AMEX60DD033262 | AMEX60DD033262 |
| AMEX60DD002920 | TET3 |
| AMEX60DD030924 | AMEX60DD030924 |
| AMEX60DD018016 | FD755_015926[nr]\|LOC340211[hs] |
| AMEX60DDU001038363 | LOC107676477[nr]\|RTL1[hs] |
| AMEX60DD045800 | LCORL |
| AMEX60DDU001037594 | AMEX60DDU001037594 |
| AMEX60DD028430 | SOGA1 |
| AMEX60DDU001030941 | AMEX60DDU001030941 |
| AMEX60DDU001016409 | DPX16_1217[nr] |
| AMEX60DD051756 | HELLS |
| AMEX60DD037670 | AMEX60DD037670 |
| AMEX60DD044229 | AB205_0135830[nr]\|USP53[hs] |
| AMEX60DDU001016046 | LOC112543511[nr] |
| AMEX60DDU001024291 | AMEX60DDU001024291 |
| AMEX60DDU001016349 | ORF2P[nr] |
| AMEX60DD000461 | GNAZ |
| AMEX60DDU001004083 | VDAC3[nr]\|VDAC2[hs] |
| AMEX60DD000586 | C13H12ORF65[nr]\|C12ORF65[hs] |
| AMEX60DDU001009121 | FUT11 |
| AMEX60DD035659 | ERLEC1 |
| AMEX60DD040172 | AMEX60DD040172 |
| AMEX60DD007929 | NCAPH2 |
| AMEX60DD038318 | DSP |
| AMEX60DDU001002715 | AMEX60DDU001002715 |
| AMEX60DDU001003928 | AMEX60DDU001003928 |
| AMEX60DD010324 | ORMDL3 |
| AMEX60DDU001037434 | ROHU_019343[nr]\|ENV[hs] |
| AMEX60DDU001016341 | AMEX60DDU001016341 |
| AMEX60DD020145 | LOC112254077[nr]\|ZNF84[hs] |

| | |
|---|---|
| AMEX60DDU001005872 | AMEX60DDU001005872 |
| AMEX60DD002191 | AMEX60DD002191 |
| AMEX60DD020617 | LOC106702552[nr] |
| AMEX60DD025187 | LOC115096578[nr] |
| AMEX60DDU001004769 | LOC108718530[nr] |
| AMEX60DD011355 | DYNC1H1 |
| AMEX60DDU001017780 | AMEX60DDU001017780 |
| AMEX60DDU001003072 | LOC106731944[nr] |
| AMEX60DDU001010949 | AMEX60DDU001010949 |
| AMEX60DDU001027642 | AMEX60DDU001027642 |
| AMEX60DDU001039525 | AMEX60DDU001039525 |
| AMEX60DDU001019663 | AMEX60DDU001019663 |
| AMEX60DD048261 | GAS6 |
| AMEX60DD004033 | H671_4G11603[nr]\|TLN2[hs] |
| AMEX60DD018010 | CADM4 |
| AMEX60DD049820 | POLD3 |
| AMEX60DDU001017908 | ROHU_016695[nr]\|HARBI1[hs] |
| AMEX60DDU001023585 | AMEX60DDU001023585 |
| AMEX60DD047872 | DR999_PMT09699[nr]\|AKAP17A[hs] |
| AMEX60DDU001008878 | AMEX60DDU001008878 |
| AMEX60DD053673 | AMEX60DD053673 |
| AMEX60DD029269 | GTPBP1 |
| AMEX60DDU001039802 | AMEX60DDU001039802 |
| AMEX60DDU001001739 | NUDT2 |
| AMEX60DD020429 | ANTKMT |
| AMEX60DDU001029920 | AMEX60DDU001029920 |
| AMEX60DD026851 | ING4 |
| AMEX60DD053603 | ETS1 |
| AMEX60DD042522 | FIG4 |
| AMEX60DD003361 | PDIA3[nr] |
| AMEX60DDU001008938 | RETREG2 |
| AMEX60DD034636 | EDARADD |
| AMEX60DD002371 | DZIP1L |
| AMEX60DD008240 | RPL18A |
| AMEX60DD031793 | UBL5[nr] |
| AMEX60DDU001023483 | AMEX60DDU001023483 |
| AMEX60DDU001038100 | LOC115396492[nr] |
| AMEX60DD035899 | FBXO11 |
| AMEX60DD028289 | CTF1[nr] |
| AMEX60DD038063 | LOC104525679[nr]\|ANLN[hs] |
| AMEX60DDU001019712 | IP6K3[nr] |
| AMEX60DD011940 | LOC115090048[nr]\|ACOT2[hs] |
| AMEX60DD005632 | AMEX60DD005632 |
| AMEX60DD049255 | AMEX60DD049255 |
| AMEX60DD040197 | HCG_1642748[hs] |

| | |
|---|---|
| AMEX60DD020192 | LOC103281476[nr]\|ZNF658[hs] |
| AMEX60DD046825 | ATP1A1.L[nr]\|ATP1A1[hs] |
| AMEX60DDU001008552 | AMEX60DDU001008552 |
| AMEX60DD012973 | SLC12A9 |
| AMEX60DD037740 | AMEX60DD037740 |
| AMEX60DDU001036520 | AMEX60DDU001036520 |
| AMEX60DDU001017648 | AMEX60DDU001017648 |
| AMEX60DD054356 | AMEX60DD054356 |
| AMEX60DD007123 | LOC115370421[nr] |
| AMEX60DD014136 | ELL |
| AMEX60DD017979 | PHLDB3.S[nr]\|PHLDB3[hs] |
| AMEX60DD056032 | LOC115093504[nr]\|STEAP3[hs] |
| AMEX60DD056275 | CATIP |
| AMEX60DD004112 | AMEX60DD004112 |
| AMEX60DD040080 | DR999_PMT05897[nr]\|PIP4P2[hs] |
| AMEX60DDU001038530 | AMEX60DDU001038530 |
| AMEX60DDU001012326 | AMEX60DDU001012326 |
| AMEX60DD011984 | LOC115089974[nr] |
| AMEX60DDU001007882 | LOC106704867[nr] |
| AMEX60DDU001032027 | AMEX60DDU001032027 |
| AMEX60DDU001010205 | LOC115815443[nr] |
| AMEX60DD053918 | RNF214 |
| AMEX60DD005467 | AMEX60DD005467 |
| AMEX60DD046525 | LOC103211298[nr]\|ZNF300[hs] |
| AMEX60DD049254 | B3GLCT |
| AMEX60DD004911 | DNAJC24 |
| AMEX60DD028834 | HSPA4 |
| AMEX60DD054308 | AMEX60DD054308 |
| AMEX60DD049742 | LOC115458736[nr]\|THAP12[hs] |
| AMEX60DD024041 | AMEX60DD024041 |
| AMEX60DDU001032811 | AMEX60DDU001032811 |
| AMEX60DDU001024067 | AMEX60DDU001024067 |
| AMEX60DDU001025190 | ZMYM4[nr] |
| AMEX60DDU001020530 | AMEX60DDU001020530 |
| AMEX60DDU001007682 | AMEX60DDU001007682 |
| AMEX60DDU001005266 | AMEX60DDU001005266 |
| AMEX60DDU001026655 | AMEX60DDU001026655 |
| AMEX60DD008501 | NDRG2 |
| AMEX60DDU001038476 | AMEX60DDU001038476 |
| AMEX60DD055481 | AMEX60DD055481 |
| AMEX60DDU001023294 | AMEX60DDU001023294 |
| AMEX60DDU001006971 | AMEX60DDU001006971 |
| AMEX60DDU001001087 | AMEX60DDU001001087 |
| AMEX60DD003138 | AMEX60DD003138 |
| AMEX60DD020349 | ASB8 |

| | |
|---|---|
| AMEX60DDU001014766 | AMEX60DDU001014766 |
| AMEX60DD043638 | LOC115080455[nr]\|ZNF630[hs] |
| AMEX60DDU001005326 | AMEX60DDU001005326 |
| AMEX60DD004596 | FEN1 |
| AMEX60DD024281 | LOC110075617[nr]\|ARF6[hs] |
| AMEX60DD049290 | LOC112323178[nr]\|POLR1D[hs] |
| AMEX60DD043387 | AMEX60DD043387 |
| AMEX60DD024386 | LOC115426842[nr] |
| AMEX60DD051264 | MXRA8 |
| AMEX60DD013000 | RANGRF |
| AMEX60DDU001018934 | AMEX60DDU001018934 |
| AMEX60DD049681 | AMEX60DD049681 |
| AMEX60DD052242 | AMEX60DD052242 |
| AMEX60DDU001006075 | DPX16_23792[nr] |
| AMEX60DDU001036652 | AMEX60DDU001036652 |
| AMEX60DDU001024188 | LDOC1 |
| AMEX60DD024384 | LOC101946356[nr]\|RNASET2[hs] |
| AMEX60DD013929 | GATAD2A |
| AMEX60DD005098 | CAT |
| AMEX60DDU001008626 | AMEX60DDU001008626 |
| AMEX60DD012372 | PRDM9[nr]\|ZNF568[hs] |
| AMEX60DD032097 | AMEX60DD032097 |
| AMEX60DDU001038791 | AMEX60DDU001038791 |
| AMEX60DDU001032920 | AMEX60DDU001032920 |
| AMEX60DDU001035220 | AMEX60DDU001035220 |
| AMEX60DD016134 | LOC106606555[nr] |
| AMEX60DDU001006797 | AMEX60DDU001006797 |
| AMEX60DD042583 | LOC102457104[nr]\|FAM172A[hs] |
| AMEX60DD045824 | PROM1 |
| AMEX60DDU001040214 | VMD2[nr] |
| AMEX60DDU001021931 | LOC113746826[nr] |
| AMEX60DD002829 | AMEX60DD002829 |
| AMEX60DDU001030359 | LOC112545447[nr] |
| AMEX60DD012164 | NUP133[nr]\|ACTC1[hs] |
| AMEX60DDU001013498 | AMEX60DDU001013498 |
| AMEX60DDU001006035 | LOC115567150[nr] |
| AMEX60DD028830 | RNF14 |
| AMEX60DD056212 | PARPI_0002074[nr]\|RRAGA[hs] |
| AMEX60DDU001018995 | D9C73_028124[nr] |
| AMEX60DD052192 | LOC109302758[nr] |
| AMEX60DD007522 | TPRKB |
| AMEX60DDU001026557 | AMEX60DDU001026557 |
| AMEX60DDU001008415 | LOC115090287[nr] |
| AMEX60DD024634 | PHYPO_G00050040[nr] |
| AMEX60DD044553 | MGST2 |

| | |
|---|---|
| AMEX60DD034778 | RRBP1 |
| AMEX60DD032406 | AMEX60DD032406 |
| AMEX60DD047775 | JADE3 |
| AMEX60DD033124 | RDH14 |
| AMEX60DDU001040058 | AMEX60DDU001040058 |
| AMEX60DDU001023315 | AMEX60DDU001023315 |
| AMEX60DDU001021482 | N/A |
| AMEX60DD053256 | AMEX60DD053256 |
| AMEX60DD006551 | CRY1 |
| AMEX60DD033762 | CEP162 |
| AMEX60DD050464 | RPL7A |
| AMEX60DDU001015446 | NAP1L1.S[nr] |
| AMEX60DD055658 | TLK1 |
| AMEX60DDU001023088 | AMEX60DDU001023088 |
| AMEX60DD006224 | SEMA3C |
| AMEX60DDU001025950 | AMEX60DDU001025950 |
| AMEX60DD050279 | DNM1 |
| AMEX60DDU001009206 | PARPI_0009705[nr] |
| AMEX60DDU001001983 | AMEX60DDU001001983 |
| AMEX60DDU001002272 | AMEX60DDU001002272 |
| AMEX60DD050067 | DR999_PMT20299[nr] |
| AMEX60DDU001006786 | AMEX60DDU001006786 |
| AMEX60DD029551 | SP1 |
| AMEX60DD011510 | AMEX60DD011510 |
| AMEX60DD053683 | AMEX60DD053683 |
| AMEX60DDU001018716 | AMEX60DDU001018716 |
| AMEX60DD038653 | CDH9 |
| AMEX60DD048519 | TLR8[hs] |
| AMEX60DD005212 | LOC115079459[nr]\|TLL2[hs] |
| AMEX60DDU001041863 | AMEX60DDU001041863 |
| AMEX60DDU001037158 | AMEX60DDU001037158 |
| AMEX60DD002644 | DGKD |
| AMEX60DD047804 | DR999_PMT11893[nr] |
| AMEX60DD041869 | C1QTNF3 |
| AMEX60DD029419 | LOC108802514[nr]\|ZNF850[hs] |
| AMEX60DDU001023182 | AMEX60DDU001023182 |
| AMEX60DDU001009754 | AMEX60DDU001009754 |
| AMEX60DD004251 | UACA |
| AMEX60DD051391 | AMEX60DD051391 |
| AMEX60DD054386 | AMEX60DD054386 |
| AMEX60DD000176 | AMEX60DD000176 |
| AMEX60DDU001027490 | XELAEV_18005457MG[nr]\|LOC340211[hs] |
| AMEX60DDU001006924 | VWA8[nr] |
| AMEX60DD028001 | LOC115474065[nr]\|SPECC1L[hs] |
| AMEX60DDU001011031 | AMEX60DDU001011031 |

| | |
|---|---|
| AMEX60DDU001031561 | AMEX60DDU001031561 |
| AMEX60DD005096 | CAT |
| AMEX60DD006054 | LOC112545658[nr] |
| AMEX60DDU001002101 | LOC115459668[nr] |
| AMEX60DD054060 | DHX33 |
| AMEX60DD041309 | LOC115079707[nr]\|LOC100287477[hs] |
| AMEX60DD038781 | CMBL |
| AMEX60DD046403 | AMEX60DD046403 |
| AMEX60DD010849 | LOC115082119[nr] |
| AMEX60DD016791 | AMEX60DD016791 |
| AMEX60DDU001006617 | DPX16_21124[nr] |
| AMEX60DDU001035628 | AMEX60DDU001035628 |
| AMEX60DD032485 | LOC114595131[nr]\|ZNF268[hs] |
| AMEX60DD001822 | MFSD1 |
| AMEX60DDU001028605 | LOC108698892[nr]\|ERV3-2[hs] |
| AMEX60DD009197 | SORT1 |
| AMEX60DDU001027290 | AMEX60DDU001027290 |
| AMEX60DDU001016155 | LOC112543511[nr] |
| AMEX60DDU001000426 | AMEX60DDU001000426 |
| AMEX60DDU001027167 | AMEX60DDU001027167 |
| AMEX60DDU001023710 | NAP1L1.S[nr] |
| AMEX60DD045291 | HMG-2[nr]\|HMGB2[hs] |
| AMEX60DD041251 | LOC103211298[nr]\|PRDM9[hs] |
| AMEX60DDU001013077 | AMEX60DDU001013077 |
| AMEX60DDU001040502 | DPX16_21124[nr] |
| AMEX60DD039816 | CYP7B1 |
| AMEX60DDU001033417 | PARPI_0007353[nr] |
| AMEX60DD009206 | LOC115482246[nr]\|CYB561D1[hs] |
| AMEX60DDU001018478 | AMEX60DDU001018478 |
| AMEX60DD020211 | LOC110070407[nr] |
| AMEX60DDU001028540 | AMEX60DDU001028540 |
| AMEX60DD019631 | LOC116043362[nr] |
| AMEX60DD036808 | ZMYM3 |
| AMEX60DD011644 | NID2[hs] |
| AMEX60DDU001027398 | GSONMT00006616001[nr] |
| AMEX60DD054421 | AMEX60DD054421 |
| AMEX60DD014519 | MYO1F |
| AMEX60DD043742 | PRDM8.S[nr]\|PRDM8[hs] |
| AMEX60DD007949 | AMEX60DD007949 |
| AMEX60DD043190 | ANXA1[nr] |
| AMEX60DD023177 | AMEX60DD023177 |
| AMEX60DD009240 | LOC101884524[nr] |
| AMEX60DD043728 | AMEX60DD043728 |
| AMEX60DD011548 | PLEKHG3 |
| AMEX60DD026980 | ARFGAP1 |

| | |
|---|---|
| AMEX60DD000851 | LOC115479550[nr]\|CLUH[hs] |
| AMEX60DDU001041163 | AMEX60DDU001041163 |
| AMEX60DDU001016855 | AMEX60DDU001016855 |
| AMEX60DD035155 | LOC115087720[nr]\|DSE[hs] |
| AMEX60DD045837 | C1QTNF7 |
| AMEX60DDU001028246 | AMEX60DDU001028246 |
| AMEX60DD030969 | NAA50 |
| AMEX60DDU001010068 | AMEX60DDU001010068 |
| AMEX60DDU001006816 | AMEX60DDU001006816 |
| AMEX60DD010674 | AMEX60DD010674 |
| AMEX60DD041215 | AMEX60DD041215 |
| AMEX60DDU001039003 | AMEX60DDU001039003 |
| AMEX60DDU001040215 | AMEX60DDU001040215 |
| AMEX60DDU001009223 | AMEX60DDU001009223 |
| AMEX60DDU001032852 | DPX16_23792[nr] |
| AMEX60DD030965 | RSAD1 |
| AMEX60DDU001036403 | AMEX60DDU001036403 |
| AMEX60DDU001021005 | AMEX60DDU001021005 |
| AMEX60DD012375 | PARPI_0014716[nr] |
| AMEX60DDU001031921 | AMEX60DDU001031921 |
| AMEX60DDU001038211 | LOC107373528[nr] |
| AMEX60DDU001014139 | AMEX60DDU001014139 |
| AMEX60DD028157 | LOC115460730[nr]\|ZNF41[hs] |
| AMEX60DD047936 | AP1S2 |
| AMEX60DD021823 | MAP3K8 |
| AMEX60DDU001032321 | LOC101658358[nr]\|WSB1[hs] |
| AMEX60DDU001041546 | AMEX60DDU001041546 |
| AMEX60DD021672 | DIP2C |
| AMEX60DD045230 | SPOCK3 |
| AMEX60DDU001009861 | LOC107982642[nr] |
| AMEX60DD056278 | CTDSP1 |
| AMEX60DD023120 | LOC115078800[nr] |
| AMEX60DD036137 | EPRS1 |
| AMEX60DD005760 | RLF |
| AMEX60DDU001006820 | AMEX60DDU001006820 |
| AMEX60DD040903 | LOC103281413[nr]\|ZNF268[hs] |
| AMEX60DD012936 | AMEX60DD012936 |
| AMEX60DDU001013229 | AMEX60DDU001013229 |
| AMEX60DD025516 | AMEX60DD025516 |
| AMEX60DDU001033987 | AMEX60DDU001033987 |
| AMEX60DDU001005705 | AMEX60DDU001005705 |
| AMEX60DDU001019765 | AMEX60DDU001019765 |
| AMEX60DD025931 | TOP3A |
| AMEX60DD010800 | DAXX |
| AMEX60DD049002 | EBPL |

| | |
| --- | --- |
| AMEX60DDU001036129 | LOC102932760[nr]\|FCN1[hs] |
| AMEX60DD030461 | CEBPG |
| AMEX60DD018198 | LOC115471837[nr]\|FMO4[hs] |
| AMEX60DD023971 | NOL8 |
| AMEX60DDU001021143 | AMEX60DDU001021143 |
| AMEX60DD022484 | SCIN |
| AMEX60DD004880 | CSTF3 |
| AMEX60DD018830 | WDR3[nr] |
| AMEX60DD022527 | CITED1 |
| AMEX60DDU001033449 | AMEX60DDU001033449 |
| AMEX60DD014946 | GSONMT00055939001[nr] |
| AMEX60DD011356 | DYNC1H1 |
| AMEX60DDU001039324 | LOC115080906[nr] |
| AMEX60DD046725 | D9C73_028310[nr] |
| AMEX60DD046752 | LOC108802115[nr] |
| AMEX60DD009717 | LOC115482026[nr]\|DDX42[hs] |
| AMEX60DD010690 | ABHD16A |
| AMEX60DDU001019700 | AMEX60DDU001019700 |
| AMEX60DD033278 | AMEX60DD033278 |
| AMEX60DD044926 | AMEX60DD044926 |
| AMEX60DD036075 | ANGEL2 |
| AMEX60DD021690 | WDR37 |
| AMEX60DD012178 | GSONMT00020031001[nr] |
| AMEX60DDU001000105 | AMEX60DDU001000105 |
| AMEX60DD007932 | LMF2 |
| AMEX60DDU001029012 | AMEX60DDU001029012 |
| AMEX60DD010233 | AMEX60DD010233 |
| AMEX60DDU001006142 | AMEX60DDU001006142 |
| AMEX60DD028441 | ROHU_028925[nr] |
| AMEX60DDU001023443 | AMEX60DDU001023443 |
| AMEX60DD006278 | PANX2 |
| AMEX60DD022255 | CALCR[nr] |
| AMEX60DD019151 | RPL5 |
| AMEX60DDU001012803 | LOC102361187[nr] |
| AMEX60DD006160 | AMEX60DD006160 |
| AMEX60DDU001025100 | AMEX60DDU001025100 |
| AMEX60DDU001011357 | AMEX60DDU001011357 |
| AMEX60DD038671 | LOC106702022[nr] |
| AMEX60DD050781 | DR999_PMT08598[nr]\|RBM18[hs] |
| AMEX60DD029807 | KRT18 |
| AMEX60DD003610 | TRPM7 |
| AMEX60DD050715 | OLFM1 |
| AMEX60DDU001023860 | LOC103911649[nr] |
| AMEX60DD056088 | LOC104273126[nr]\|MYLK[hs] |
| AMEX60DDU001019497 | AMEX60DDU001019497 |

| | |
|---|---|
| AMEX60DD052938 | TWNK |
| AMEX60DDU001003735 | AMEX60DDU001003735 |
| AMEX60DDU001020677 | AMEX60DDU001020677 |
| AMEX60DDU001032897 | AMEX60DDU001032897 |
| AMEX60DD023874 | FLNB |
| AMEX60DDU001033437 | AMEX60DDU001033437 |
| AMEX60DD033396 | ARHGEF10 |
| AMEX60DDU001026469 | AMEX60DDU001026469 |
| AMEX60DD030504 | AMEX60DD030504 |
| AMEX60DD046560 | PRDM9 |
| AMEX60DDU001005496 | LOC106702273[nr] |
| AMEX60DD049893 | NUP98 |
| AMEX60DD047067 | AMEX60DD047067 |
| AMEX60DD041800 | WDR7 |
| AMEX60DDU001024199 | AMEX60DDU001024199 |
| AMEX60DD010676 | AMEX60DD010676 |
| AMEX60DDU001003509 | LOC102461666[nr] |
| AMEX60DDU001005934 | LOC107575093[nr] |
| AMEX60DDU001000001 | AMEX60DDU001000001 |
| AMEX60DDU001010080 | AMEX60DDU001010080 |
| AMEX60DDU001039776 | AMEX60DDU001039776 |
| AMEX60DD012227 | PRORP |
| AMEX60DD026498 | LOC103281476[nr]\|ZFP2[hs] |
| AMEX60DD033009 | AMEX60DD033009 |
| AMEX60DD014527 | ACER1 |
| AMEX60DD039455 | YES1 |
| AMEX60DD013623 | AMEX60DD013623 |
| AMEX60DD010063 | ZNF385C[nr]\|ZNF385D[hs] |
| AMEX60DD038783 | LOC115476560[nr]\|ZNF41[hs] |
| AMEX60DD000612 | ZCCHC8 |
| AMEX60DD048003 | LOC100662857[nr]\|RANBP2[hs] |
| AMEX60DDU001042153 | AMEX60DDU001042153 |
| AMEX60DD021534 | N/A |
| AMEX60DD021819 | AMEX60DD021819 |
| AMEX60DD008989 | LOC101878153[nr]\|YOD1[hs] |
| AMEX60DDU001002731 | LOC102461666[nr] |
| AMEX60DDU001006577 | LOC115371064[nr] |
| AMEX60DD044494 | CAAP1 |
| AMEX60DD012431 | AMEX60DD012431 |
| AMEX60DDU001018589 | AMEX60DDU001018589 |
| AMEX60DDU001015922 | AMEX60DDU001015922 |
| AMEX60DDU001011259 | PARPI_0022647[nr] |
| AMEX60DDU001034979 | AMEX60DDU001034979 |
| AMEX60DDU001035135 | KCNQ5 |
| AMEX60DD017830 | AMEX60DD017830 |

| | |
| --- | --- |
| AMEX60DD015204 | POLR3C |
| AMEX60DD026231 | AMEX60DD026231 |
| AMEX60DDU001002764 | AMEX60DDU001002764 |
| AMEX60DD023393 | PODXL2[nr] |
| AMEX60DDU001018637 | AMEX60DDU001018637 |
| AMEX60DD023861 | PDHB |
| AMEX60DDU001031990 | AMEX60DDU001031990 |
| AMEX60DD027566 | STAU1 |
| AMEX60DD034588 | AMEX60DD034588 |
| AMEX60DD019266 | NEGR1 |
| AMEX60DDU001003877 | RTL1 |
| AMEX60DD048130 | SLC25A6 |
| AMEX60DDU001014997 | AMEX60DDU001014997 |
| AMEX60DD023893 | AMEX60DD023893 |
| AMEX60DD048721 | AMEX60DD048721 |
| AMEX60DDU001030202 | AMEX60DDU001030202 |
| AMEX60DD035032 | ZC3H6 |
| AMEX60DDU001000230 | AMEX60DDU001000230 |
| AMEX60DDU001007758 | AMEX60DDU001007758 |
| AMEX60DDU001001603 | AMEX60DDU001001603 |
| AMEX60DDU001005562 | AMEX60DDU001005562 |
| AMEX60DD044517 | LOC111772992[nr] |
| AMEX60DD001249 | PARPI_0027357[nr] |
| AMEX60DD006215 | LOC115099014[nr]\|UPF2[hs] |
| AMEX60DD016424 | GRWD1 |
| AMEX60DD001171 | OSBP2 |
| AMEX60DD034468 | CFAP161[nr] |
| AMEX60DDU001033344 | AMEX60DDU001033344 |
| AMEX60DD044195 | LOC398377[nr]\|ADH1B[hs] |
| AMEX60DDU001002947 | AMEX60DDU001002947 |
| AMEX60DD010482 | PBX2[nr] |
| AMEX60DDU001031799 | AMEX60DDU001031799 |
| AMEX60DD001299 | AMEX60DD001299 |
| AMEX60DD046453 | LYRM2 |
| AMEX60DD016624 | LOC115096098[nr] |
| AMEX60DD038493 | AMEX60DD038493 |
| AMEX60DDU001014108 | MYH2[hs] |
| AMEX60DD042852 | LOX |
| AMEX60DD012119 | AVEN |
| AMEX60DD014927 | SBP1[nr]\|SELENBP1[hs] |
| AMEX60DD014015 | SLC35E1 |
| AMEX60DD001522 | AMEX60DD001522 |
| AMEX60DD039923 | AMEX60DD039923 |
| AMEX60DD007152 | LOC115074683[nr]\|MPEG1[hs] |
| AMEX60DD035700 | AMEX60DD035700 |

| | |
|---|---|
| AMEX60DDU001015568 | LOC111973069[nr] |
| AMEX60DD001814 | CARD8[nr] |
| AMEX60DD031916 | LOC115080752[nr]\|RNF11[hs] |
| AMEX60DD011891 | AMEX60DD011891 |
| AMEX60DDU001031052 | AMEX60DDU001031052 |
| AMEX60DD008370 | NFYB |
| AMEX60DDU001015507 | AMEX60DDU001015507 |
| AMEX60DDU001030681 | AMEX60DDU001030681 |
| AMEX60DD051398 | GBF1 |
| AMEX60DDU001018747 | AMEX60DDU001018747 |
| AMEX60DD038638 | KDSR.L[nr]\|KDSR[hs] |
| AMEX60DDU001017046 | AMEX60DDU001017046 |
| AMEX60DDU001011915 | AMEX60DDU001011915 |
| AMEX60DDU001005532 | AMEX60DDU001005532 |
| AMEX60DD035882 | AMEX60DD035882 |
| AMEX60DD050429 | TTF1 |
| AMEX60DD054244 | BUD23.L[nr]\|BUD23[hs] |
| AMEX60DD016944 | DR999_PMT01795[nr]\|DPY19L3[hs] |
| AMEX60DD029597 | ENDOUL2[nr]\|ENDOU[hs] |
| AMEX60DDU001012086 | AMEX60DDU001012086 |
| AMEX60DDU001031998 | AMEX60DDU001031998 |
| AMEX60DDU001005901 | LOC106527161[nr] |
| AMEX60DD030993 | SPAG9 |
| AMEX60DDU001014270 | AMEX60DDU001014270 |
| AMEX60DDU001007664 | AMEX60DDU001007664 |
| AMEX60DDU001011054 | LOC104952435[nr] |
| AMEX60DDU001009427 | AMEX60DDU001009427 |
| AMEX60DD032918 | SUPT3H |
| AMEX60DDU001009626 | AMEX60DDU001009626 |
| AMEX60DD034919 | MAP3K4 |
| AMEX60DDU001032543 | AMEX60DDU001032543 |
| AMEX60DDU001009764 | AMEX60DDU001009764 |
| AMEX60DD016196 | LRRC4B |
| AMEX60DD030544 | GAS7 |
| AMEX60DD043300 | PSAT1 |
| AMEX60DD006968 | BORCS5 |
| AMEX60DD022375 | LOC115084272[nr]\|PON2[hs] |
| AMEX60DD015887 | LOC115076239[nr] |
| AMEX60DDU001006882 | AMEX60DDU001006882 |
| AMEX60DDU001009127 | LOC104037789[nr]\|SEC24C[hs] |
| AMEX60DD032842 | PAQR8 |
| AMEX60DD000488 | DR999_PMT16716[nr]\|SPPL3[hs] |
| AMEX60DDU001035002 | AMEX60DDU001035002 |
| AMEX60DD053148 | AMEX60DD053148 |
| AMEX60DDU001042243 | AMEX60DDU001042243 |

| | |
| --- | --- |
| AMEX60DD055521 | AMEX60DD055521 |
| AMEX60DDU001038102 | LOC107688880[nr] |
| AMEX60DDU001005920 | LOC112543511[nr] |
| AMEX60DD055766 | KCNH7 |
| AMEX60DDU001023364 | PARPI_0032991[nr] |
| AMEX60DD010500 | AMEX60DD010500 |
| AMEX60DDU001016660 | CCDC57[nr] |
| AMEX60DDU001022753 | AMEX60DDU001022753 |
| AMEX60DDU001027022 | AMEX60DDU001027022 |
| AMEX60DD006095 | AMEX60DD006095 |
| AMEX60DDU001033264 | ROHU_016906[nr] |
| AMEX60DD012594 | SPEN[nr] |
| AMEX60DD032905 | CYP2C9[hs] |
| AMEX60DDU001018147 | LOC107575093[nr] |
| AMEX60DD053187 | AFAP1L2 |
| AMEX60DD041447 | CD300C[nr]\|CD300LF[hs] |
| AMEX60DDU001022517 | AMEX60DDU001022517 |
| AMEX60DD013496 | AMEX60DD013496 |
| AMEX60DDU001005018 | CCDC57[nr] |
| AMEX60DDU001039306 | AMEX60DDU001039306 |
| AMEX60DDU001004650 | AMEX60DDU001004650 |
| AMEX60DD031780 | LOC115080648[nr]\|DSN1[hs] |
| AMEX60DDU001009998 | AMEX60DDU001009998 |
| AMEX60DD041547 | CNTFR[hs] |
| AMEX60DDU001030613 | AMEX60DDU001030613 |
| AMEX60DD028216 | AMEX60DD028216 |
| AMEX60DDU001016056 | AMEX60DDU001016056 |
| AMEX60DD054832 | DR999_PMT17510[nr]\|PHF12[hs] |
| AMEX60DD007012 | SSBP1 |
| AMEX60DD056039 | ESYT3 |
| AMEX60DD021902 | AMEX60DD021902 |
| AMEX60DDU001023106 | LOC106098505[nr] |
| AMEX60DDU001019884 | AMEX60DDU001019884 |
| AMEX60DD041784 | POLI |
| AMEX60DDU001031664 | AMEX60DDU001031664 |
| AMEX60DD028803 | DUI87_26602[nr]\|KCTD16[hs] |
| AMEX60DD016767 | LOC108714033[nr]\|CRY1[hs] |
| AMEX60DD036481 | XPO5[nr] |
| AMEX60DD018190 | FAM78B |
| AMEX60DD052603 | NOC3L |
| AMEX60DD034261 | ENPP3 |
| AMEX60DDU001024708 | AMEX60DDU001024708 |
| AMEX60DD001954 | AMEX60DD001954 |
| AMEX60DD043151 | PTAR1 |
| AMEX60DD047564 | SLC19A2 |

| | |
|---|---|
| AMEX60DDU001032759 | LOC107716806[nr]\|ENV[hs] |
| AMEX60DD026978 | BIRC7[nr]\|XIAP[hs] |
| AMEX60DDU001019500 | LOC107982656[nr] |
| AMEX60DD032758 | AMEX60DD032758 |
| AMEX60DD021905 | SKIDA1 |
| AMEX60DDU001019162 | AMEX60DDU001019162 |
| AMEX60DDU001015209 | AMEX60DDU001015209 |
| AMEX60DDU001015777 | AMEX60DDU001015777 |
| AMEX60DD001933 | RNF13 |
| AMEX60DD009933 | LOC115074535[nr]\|RETSAT[hs] |
| AMEX60DD037358 | AMEX60DD037358 |
| AMEX60DD054047 | AMEX60DD054047 |
| AMEX60DD016175 | MAG |
| AMEX60DD020023 | AMEX60DD020023 |
| AMEX60DD026508 | OR1F1[hs] |
| AMEX60DD019373 | AMEX60DD019373 |
| AMEX60DD017664 | GARRE1 |
| AMEX60DDU001033420 | AMEX60DDU001033420 |
| AMEX60DDU001023059 | LOC106731856[nr] |
| AMEX60DDU001004771 | AMEX60DDU001004771 |
| AMEX60DDU001001236 | AMEX60DDU001001236 |
| AMEX60DDU001037576 | AMEX60DDU001037576 |
| AMEX60DD008797 | LOC114595149[nr] |
| AMEX60DD023281 | AMEX60DD023281 |
| AMEX60DD014807 | LOC115458134[nr] |
| AMEX60DD035571 | MTHFD1L |
| AMEX60DD049374 | PARP4 |
| AMEX60DDU001026892 | AMEX60DDU001026892 |
| AMEX60DD036240 | AB205_0079220[nr]\|GALNT14[hs] |
| AMEX60DDU001017374 | AMEX60DDU001017374 |
| AMEX60DD043373 | RPS6 |
| AMEX60DDU001011520 | LOC108797154[nr] |
| AMEX60DDU001015075 | AMEX60DDU001015075 |
| AMEX60DD003604 | MIEN1 |
| AMEX60DD006165 | CAP1 |
| AMEX60DD003895 | LOXL1 |
| AMEX60DDU001003760 | LOC111946802[nr]\|RTL1[hs] |
| AMEX60DDU001009230 | LOC112547415[nr] |
| AMEX60DD010455 | LOC115085688[nr]\|TRIM27[hs] |
| AMEX60DDU001010998 | XELAEV_18045817MG[nr] |
| AMEX60DDU001015314 | AMEX60DDU001015314 |
| AMEX60DDU001014706 | LOC103278924[nr] |
| AMEX60DDU001017385 | AMEX60DDU001017385 |
| AMEX60DD036011 | BICRAL |
| AMEX60DD019988 | AMEX60DD019988 |

| | |
|---|---|
| AMEX60DD040250 | CTHRC1 |
| AMEX60DD053247 | ROHU_009640[nr] |
| AMEX60DDU001023186 | AMEX60DDU001023186 |
| AMEX60DDU001007848 | LOC108230932[nr] |
| AMEX60DD012473 | AMEX60DD012473 |
| AMEX60DD014923 | SBP1[nr]\|SELENBP1[hs] |
| AMEX60DD023821 | ARPC3 |
| AMEX60DD018412 | DUSP12 |
| AMEX60DD017859 | SMYD3[nr] |
| AMEX60DDU001000096 | AMEX60DDU001000096 |
| AMEX60DDU001010877 | AMEX60DDU001010877 |
| AMEX60DD055297 | CALCRL |
| AMEX60DD053942 | APOA4.S[nr]\|APOA4[hs] |
| AMEX60DD026314 | CASP2 |
| AMEX60DDU001001184 | AMEX60DDU001001184 |
| AMEX60DDU001012278 | AMEX60DDU001012278 |
| AMEX60DDU001013885 | AMEX60DDU001013885 |
| AMEX60DD026285 | ALG1[nr] |
| AMEX60DD007077 | TMEM178B |
| AMEX60DD032560 | ZNF513 |
| AMEX60DD028630 | RPN2 |
| AMEX60DD011268 | AMEX60DD011268 |
| AMEX60DDU001022257 | UY3_18610[nr] |
| AMEX60DDU001008477 | AMEX60DDU001008477 |
| AMEX60DD021413 | AMEX60DD021413 |
| AMEX60DD007050 | TMEM140[nr] |
| AMEX60DDU001001241 | AMEX60DDU001001241 |
| AMEX60DDU001027160 | AMEX60DDU001027160 |
| AMEX60DDU001000709 | EOD39_21900[nr]\|HCG42061[hs] |
| AMEX60DDU001033069 | AMEX60DDU001033069 |
| AMEX60DD006613 | AMEX60DD006613 |
| AMEX60DD042834 | AMEX60DD042834 |
| AMEX60DDU001015576 | AMEX60DDU001015576 |
| AMEX60DDU001001302 | AMEX60DDU001001302 |
| AMEX60DD000250 | PI4KA |
| AMEX60DDU001036781 | DPX16_21124[nr] |
| AMEX60DD014938 | POGZ |
| AMEX60DD020395 | LOC115476684[nr]\|C8ORF33[hs] |
| AMEX60DD043158 | AMEX60DD043158 |
| AMEX60DD018265 | CIB84_008006[nr]\|FAM20B[hs] |
| AMEX60DD039532 | AMEX60DD039532 |
| AMEX60DD038093 | CDK13 |
| AMEX60DDU001015218 | AMEX60DDU001015218 |
| AMEX60DD011869 | JKAMP |
| AMEX60DDU001028022 | AMEX60DDU001028022 |

| | |
|---|---|
| AMEX60DD031502 | DR999_PMT11548[nr]\|LRRC45[hs] |
| AMEX60DDU001036055 | LOC109200410[nr] |
| AMEX60DD050449 | GTF3C5[nr] |
| AMEX60DDU001004331 | AMEX60DDU001004331 |
| AMEX60DD036857 | LOC115083636[nr]\|ZNF208[hs] |
| AMEX60DD030406 | KCNIP1 |
| AMEX60DD025285 | FERMT3 |
| AMEX60DD001633 | CCDC39.L[nr]\|CCDC39[hs] |
| AMEX60DD022020 | ULK4[nr] |
| AMEX60DD007137 | LOC115075107[nr] |
| AMEX60DD002795 | NUDT18 |
| AMEX60DDU001005855 | GSONMT00035927001[nr] |
| AMEX60DD051515 | AMEX60DD051515 |
| AMEX60DDU001016285 | LOC115815443[nr]\|RTL1[hs] |
| AMEX60DD032774 | PNOC |
| AMEX60DD010855 | AMEX60DD010855 |
| AMEX60DD036999 | OPHN1 |
| AMEX60DDU001041937 | AMEX60DDU001041937 |
| AMEX60DD042754 | AMEX60DD042754 |
| AMEX60DDU001030870 | AMEX60DDU001030870 |
| AMEX60DD010497 | AMEX60DD010497 |
| AMEX60DD026712 | AMEX60DD026712 |
| AMEX60DDU001032269 | AMEX60DDU001032269 |
| AMEX60DDU001017122 | AMEX60DDU001017122 |
| AMEX60DD050719 | RXRA[nr] |
| AMEX60DD007601 | AGL |
| AMEX60DD029961 | PRPH |
| AMEX60DD018145 | APOC1[nr] |
| AMEX60DD000184 | LOC104632589[nr] |
| AMEX60DD029935 | SUOX |
| AMEX60DDU001010703 | AMEX60DDU001010703 |
| AMEX60DDU001007795 | AMEX60DDU001007795 |
| AMEX60DD044381 | RBM43 |
| AMEX60DDU001003022 | AMEX60DDU001003022 |
| AMEX60DDU001037539 | LOC112545658[nr] |
| AMEX60DDU001029973 | PARPI_0006348[nr] |
| AMEX60DDU001029509 | LOC112543511[nr] |
| AMEX60DDU001006532 | LOC115557170[nr] |
| AMEX60DD005223 | LOC115079457[nr]\|TLL2[hs] |
| AMEX60DD001367 | UBE2D1[nr]\|UBE2D4[hs] |
| AMEX60DD054167 | EIF4H |
| AMEX60DD027276 | AMEX60DD027276 |
| AMEX60DD044542 | SCOC |
| AMEX60DD019396 | USP1 |
| AMEX60DD051851 | AMEX60DD051851 |

| | |
|---|---|
| AMEX60DD003438 | UBAP1L |
| AMEX60DD012579 | AMEX60DD012579 |
| AMEX60DDU001035933 | AMEX60DDU001035933 |
| AMEX60DD039213 | ZNF407 |
| AMEX60DD003352 | HYPK[nr] |
| AMEX60DDU001007333 | AMEX60DDU001007333 |
| AMEX60DDU001028712 | ERVK-19[nr] |
| AMEX60DD024235 | TCTA |
| AMEX60DD003980 | COX5A |
| AMEX60DDU001016112 | LOC103278924[nr] |
| AMEX60DDU001015119 | AMEX60DDU001015119 |
| AMEX60DD002168 | DOCK10.S[nr]\|DOCK10[hs] |
| AMEX60DD002016 | LOC112547415[nr] |
| AMEX60DDU001009145 | SEC24C |
| AMEX60DD020975 | LOC108708171[nr]\|UXT[hs] |
| AMEX60DD004564 | LOC115083494[nr]\|HARBI1[hs] |
| AMEX60DD035208 | TTC27 |
| AMEX60DD020254 | AMEX60DD020254 |
| AMEX60DD020527 | AMEX60DD020527 |
| AMEX60DD022963 | AMEX60DD022963 |
| AMEX60DD003401 | SMAD3 |
| AMEX60DD049348 | LATS2[nr] |
| AMEX60DDU001007585 | AMEX60DDU001007585 |
| AMEX60DDU001030070 | LOC108698892[nr]\|TMEM161B[hs] |
| AMEX60DD014890 | AMEX60DD014890 |
| AMEX60DDU001022371 | AMEX60DDU001022371 |
| AMEX60DDU001040470 | AMEX60DDU001040470 |
| AMEX60DD032310 | LOC108803380[nr]\|ZNF79[hs] |
| AMEX60DDU001016833 | AMEX60DDU001016833 |
| AMEX60DD002858 | AMEX60DD002858 |
| AMEX60DDU001013827 | AMEX60DDU001013827 |
| AMEX60DDU001032131 | AMEX60DDU001032131 |
| AMEX60DDU001025208 | AMEX60DDU001025208 |
| AMEX60DD006708 | PYROXD1 |
| AMEX60DD000415 | MED15 |
| AMEX60DD049027 | AMEX60DD049027 |
| AMEX60DD045657 | SMIM14 |
| AMEX60DD016923 | IGSF8 |
| AMEX60DD024011 | AMEX60DD024011 |
| AMEX60DD030959 | MRPL27 |
| AMEX60DDU001018231 | AMEX60DDU001018231 |
| AMEX60DD036622 | ZNF432[nr]\|ZNF268[hs] |
| AMEX60DDU001035484 | AMEX60DDU001035484 |
| AMEX60DD008785 | MICAL1[nr]\|MICAL3[hs] |
| AMEX60DD037200 | THOC2 |

| | |
|---|---|
| AMEX60DDU001004207 | AMEX60DDU001004207 |
| AMEX60DDU001003329 | AMEX60DDU001003329 |
| AMEX60DDU001002381 | AMEX60DDU001002381 |
| AMEX60DD026113 | PARPI_0001372[nr]\|GIN1[hs] |
| AMEX60DDU001036594 | AMEX60DDU001036594 |
| AMEX60DD008730 | BAK1 |
| AMEX60DDU001012251 | AMEX60DDU001012251 |
| AMEX60DD026977 | NKAIN4 |
| AMEX60DD053013 | AMEX60DD053013 |
| AMEX60DDU001026801 | AMEX60DDU001026801 |
| AMEX60DD048167 | AMEX60DD048167 |
| AMEX60DDU001004880 | LOC107982642[nr] |
| AMEX60DDU001029640 | VMD2[nr] |
| AMEX60DD017166 | AMEX60DD017166 |
| AMEX60DD037187 | STAG2 |
| AMEX60DDU001018705 | AMEX60DDU001018705 |
| AMEX60DD029166 | EMP1 |
| AMEX60DD050404 | AMEX60DD050404 |
| AMEX60DDU001037174 | LOC102461666[nr] |
| AMEX60DDU001006124 | AMEX60DDU001006124 |
| AMEX60DDU001010831 | AMEX60DDU001010831 |
| AMEX60DDU001026911 | LOC102461666[nr] |
| AMEX60DD033972 | AMEX60DD033972 |
| AMEX60DDU001039152 | AMEX60DDU001039152 |
| AMEX60DDU001001909 | AMEX60DDU001001909 |
| AMEX60DD000601 | DENR |
| AMEX60DDU001001822 | AMEX60DDU001001822 |
| AMEX60DD047004 | AMEX60DD047004 |
| AMEX60DD035438 | EFEMP1 |
| AMEX60DDU001012617 | LOC114595149[nr] |
| AMEX60DDU001016818 | AMEX60DDU001016818 |
| AMEX60DDU001028978 | AMEX60DDU001028978 |
| AMEX60DD041022 | ADCK5 |
| AMEX60DD000500 | COQ5 |
| AMEX60DDU001031063 | AMEX60DDU001031063 |
| AMEX60DD054672 | SKA2 |
| AMEX60DD006220 | UCMA |
| AMEX60DD052369 | FBXO42 |
| AMEX60DD009862 | CCDC103 |
| AMEX60DDU001029184 | AMEX60DDU001029184 |
| AMEX60DD050930 | FBXW5 |
| AMEX60DDU001006420 | TNFRSF19 |
| AMEX60DD027014 | MYT1 |
| AMEX60DD003987 | ULK3 |
| AMEX60DD052144 | HSPG2 |

| | |
| --- | --- |
| AMEX60DD036313 | DR999_PMT07120[nr]\|WDR43[hs] |
| AMEX60DD043799 | AMEX60DD043799 |
| AMEX60DD007836 | LOC102241870[nr]\|RPL24[hs] |
| AMEX60DD040651 | LOC104528811[nr]\|PLCG1[hs] |
| AMEX60DD001189 | SLC7A4 |
| AMEX60DD020658 | TSR3 |
| AMEX60DD011407 | GSKIP |
| AMEX60DD020994 | AMEX60DD020994 |
| AMEX60DDU001011354 | AMEX60DDU001011354 |
| AMEX60DDU001001704 | LOC102351810[nr] |
| AMEX60DDU001014481 | LOC102351810[nr] |
| AMEX60DD005306 | NR1H3 |
| AMEX60DD031407 | RBFOX3 |
| AMEX60DD051041 | TPRN |
| AMEX60DDU001008429 | AMEX60DDU001008429 |
| AMEX60DD011841 | EGK_18260[nr]\|SNAPC1[hs] |
| AMEX60DD047623 | CASK |
| AMEX60DDU001007952 | AMEX60DDU001007952 |
| AMEX60DD048699 | AMEX60DD048699 |
| AMEX60DD022815 | AMEX60DD022815 |
| AMEX60DD015219 | ARHGEF2 |
| AMEX60DD002373 | DZIP1L |
| AMEX60DD006900 | KDM5A |
| AMEX60DDU001027855 | AMEX60DDU001027855 |
| AMEX60DDU001025076 | HNRNPA1[nr] |
| AMEX60DD000572 | TMED2.L[nr]\|TMED2[hs] |
| AMEX60DD046588 | AMEX60DD046588 |
| AMEX60DDU001011529 | AMEX60DDU001011529 |
| AMEX60DDU001017691 | ROHU_007131[nr] |
| AMEX60DD024621 | AMEX60DD024621 |
| AMEX60DD014845 | MTX1 |
| AMEX60DDU001022795 | AMEX60DDU001022795 |
| AMEX60DDU001042205 | AMEX60DDU001042205 |
| AMEX60DDU001008741 | AMEX60DDU001008741 |
| AMEX60DD010665 | LOC115468181[nr]\|BTN2A2[hs] |
| AMEX60DD010991 | AMEX60DD010991 |
| AMEX60DD001184 | NDUFB1 |
| AMEX60DD025362 | HARBI1[hs] |
| AMEX60DD005186 | EXT2 |
| AMEX60DD020692 | DNAAF5 |
| AMEX60DD051758 | AMEX60DD051758 |
| AMEX60DDU001032429 | AMEX60DDU001032429 |
| AMEX60DDU001020270 | LOC107294205[nr]\|GTF2IRD2B[hs] |
| AMEX60DDU001036678 | AMEX60DDU001036678 |
| AMEX60DDU001033956 | AMEX60DDU001033956 |

| | |
|---|---|
| AMEX60DD021034 | MBD1.L[nr] |
| AMEX60DD034112 | THAP9 |
| AMEX60DD030031 | RNF145 |
| AMEX60DDU001033650 | N310_13026[nr] |
| AMEX60DD051030 | RNF208 |
| AMEX60DD053397 | LOC112547415[nr] |
| AMEX60DD003406 | C1H15ORF61[nr]\|C15ORF61[hs] |
| AMEX60DDU001021065 | AMEX60DDU001021065 |
| AMEX60DD034997 | AMEX60DD034997 |
| AMEX60DDU001032769 | AMEX60DDU001032769 |
| AMEX60DD006403 | SLC26A5 |
| AMEX60DD051137 | EXOSC10 |
| AMEX60DD037160 | SMARCA1 |
| AMEX60DDU001020997 | AMEX60DDU001020997 |
| AMEX60DD004134 | E2I00_004971[nr]\|EDC3[hs] |
| AMEX60DD033297 | NEWT[nr]\|ID2[hs] |
| AMEX60DDU001017114 | AMEX60DDU001017114 |
| AMEX60DD022246 | SAMD9L |
| AMEX60DDU001020781 | LOC106523282[nr] |
| AMEX60DD006435 | SCUBE1 |
| AMEX60DD034579 | DR999_PMT10036[nr]\|DACT2[hs] |
| AMEX60DD024999 | LRFN4[nr]\|LRFN5[hs] |
| AMEX60DD005372 | PTAFR |
| AMEX60DDU001006706 | AMEX60DDU001006706 |
| AMEX60DDU001031028 | AMEX60DDU001031028 |
| AMEX60DD036588 | RAMAC |
| AMEX60DDU001024121 | AMEX60DDU001024121 |
| AMEX60DD030612 | LOC115090774[nr]\|FN3KRP[hs] |
| AMEX60DD041414 | GBA2 |
| AMEX60DDU001018602 | AMEX60DDU001018602 |
| AMEX60DDU001004721 | AMEX60DDU001004721 |
| AMEX60DD024147 | LOC103052550[nr]\|FANCD2[hs] |
| AMEX60DDU001037665 | AMEX60DDU001037665 |
| AMEX60DDU001015377 | LOC108698892[nr]\|ERV3-2[hs] |
| AMEX60DD054454 | AMEX60DD054454 |
| AMEX60DD019271 | ZRANB2 |
| AMEX60DDU001038252 | AMEX60DDU001038252 |
| AMEX60DDU001001094 | LOC102361187[nr] |
| AMEX60DD020681 | AMEX60DD020681 |
| AMEX60DDU001028353 | AMEX60DDU001028353 |
| AMEX60DDU001040186 | ROHU_014185[nr] |
| AMEX60DDU001032001 | LOC115371027[nr] |
| AMEX60DDU001028552 | AMEX60DDU001028552 |
| AMEX60DDU001006963 | ANAPL_15048[nr] |
| AMEX60DDU001036036 | PARPI_0006348[nr] |

| | |
|---|---|
| AMEX60DDU001040051 | VMD2[nr] |
| AMEX60DD031965 | GCDH[nr] |
| AMEX60DD006779 | ETFRF1 |
| AMEX60DDU001026611 | ROHU_037419[nr] |
| AMEX60DD036148 | MARK1 |
| AMEX60DDU001028861 | AMEX60DDU001028861 |
| AMEX60DDU001029552 | Y1Q_0009439[nr] |
| AMEX60DD010474 | AMEX60DD010474 |
| AMEX60DD026063 | LOC108718675[nr] |
| AMEX60DD018926 | AMEX60DD018926 |
| AMEX60DD008259 | USP44 |
| AMEX60DDU001003024 | AMEX60DDU001003024 |
| AMEX60DD047388 | AMEX60DD047388 |
| AMEX60DD034153 | ASF1A |
| AMEX60DDU001002706 | AMEX60DDU001002706 |
| AMEX60DDU001029676 | AMEX60DDU001029676 |
| AMEX60DD000841 | GRK3 |
| AMEX60DDU001029537 | LOC115572203[nr] |
| AMEX60DDU001031171 | AMEX60DDU001031171 |
| AMEX60DDU001003513 | AMEX60DDU001003513 |
| AMEX60DD048380 | SAT1[nr] |
| AMEX60DDU001015015 | AMEX60DDU001015015 |
| AMEX60DDU001010180 | LOC115371064[nr] |
| AMEX60DDU001034400 | E1301_TTI022187[nr] |
| AMEX60DDU001041338 | AMEX60DDU001041338 |
| AMEX60DD025227 | EFEMP2 |
| AMEX60DD014937 | PSMB4.S[nr]\|PSMB4[hs] |
| AMEX60DD021107 | MHC-1[nr]\|MYH6[hs] |
| AMEX60DD008401 | WASHC4 |
| AMEX60DDU001001519 | PARPI_0001478[nr] |
| AMEX60DD055560 | SESTD1 |
| AMEX60DDU001039984 | AMEX60DDU001039984 |
| AMEX60DDU001027298 | AMEX60DDU001027298 |
| AMEX60DDU001032907 | AMEX60DDU001032907 |
| AMEX60DDU001010424 | AMEX60DDU001010424 |
| AMEX60DD015749 | SDHC |
| AMEX60DD049846 | ATG16L2 |
| AMEX60DDU001028204 | LOC115418094[nr]\|ERVFC1[hs] |
| AMEX60DD017057 | VPS9D1 |
| AMEX60DD019519 | PCSK9[nr] |
| AMEX60DD002254 | AMEX60DD002254 |
| AMEX60DDU001013906 | AMEX60DDU001013906 |
| AMEX60DD050282 | CIZ1 |
| AMEX60DDU001029771 | AMEX60DDU001029771 |
| AMEX60DD004037 | AMEX60DD004037 |

| | |
|---|---|
| AMEX60DDU001036871 | LOC114595149[nr] |
| AMEX60DDU001014735 | XELAEV_18023496MG[nr] |
| AMEX60DDU001003243 | AMEX60DDU001003243 |
| AMEX60DDU001002263 | LOC108697122[nr] |
| AMEX60DDU001039055 | AMEX60DDU001039055 |
| AMEX60DD047046 | POU2F1 |
| AMEX60DD009202 | ATXN7L2[nr] |
| AMEX60DD020693 | CCH79_00018724[nr]\|PRKAR1B[hs] |
| AMEX60DDU001013765 | LOC101595094[nr]\|ZNF84[hs] |
| AMEX60DDU001031769 | AMEX60DDU001031769 |
| AMEX60DD051812 | PKD2L1 |
| AMEX60DDU001008595 | AMEX60DDU001008595 |
| AMEX60DDU001030030 | AMEX60DDU001030030 |
| AMEX60DDU001013413 | AMEX60DDU001013413 |
| AMEX60DD026294 | RHBDL1 |
| AMEX60DD019198 | AMEX60DD019198 |
| AMEX60DD040054 | AMEX60DD040054 |
| AMEX60DDU001007150 | MRPL55 |
| AMEX60DD036167 | MIA3[nr]\|KIAA0268[hs] |
| AMEX60DDU001007893 | AMEX60DDU001007893 |
| AMEX60DDU001015614 | AMEX60DDU001015614 |
| AMEX60DDU001037089 | AMEX60DDU001037089 |
| AMEX60DDU001039756 | AMEX60DDU001039756 |
| AMEX60DD045194 | NAF1 |
| AMEX60DD020444 | KIAA0556 |
| AMEX60DDU001012248 | AMEX60DDU001012248 |
| AMEX60DDU001022180 | LOC115469652[nr]\|RNASEH1[hs] |
| AMEX60DD048093 | LOC115093118[nr]\|SLC9A2[hs] |
| AMEX60DDU001003177 | AMEX60DDU001003177 |
| AMEX60DD034667 | TCTE3 |
| AMEX60DDU001002436 | AMEX60DDU001002436 |
| AMEX60DD013180 | GPC2[nr]\|GPC6[hs] |
| AMEX60DDU001035062 | AMEX60DDU001035062 |
| AMEX60DD026396 | N/A |
| AMEX60DDU001008249 | AMEX60DDU001008249 |
| AMEX60DD038676 | P4HB[nr] |
| AMEX60DD030650 | LOC112970887[nr] |
| AMEX60DD054050 | SGSM2 |
| AMEX60DD036969 | AMEX60DD036969 |
| AMEX60DDU001013292 | AMEX60DDU001013292 |
| AMEX60DD037711 | AMEX60DD037711 |
| AMEX60DD025421 | LOC115088534[nr]\|HARBI1[hs] |
| AMEX60DDU001031954 | LOC107553515[nr]\|CLCN3[hs] |
| AMEX60DDU001020178 | AMEX60DDU001020178 |
| AMEX60DDU001005389 | SMNDC1 |

| | |
|---|---|
| AMEX60DD022572 | CFAP410 |
| AMEX60DD039506 | LOC114053732[nr]\|RMC1[hs] |
| AMEX60DD052143 | HSPG2 |
| AMEX60DDU001041247 | AMEX60DDU001041247 |
| AMEX60DD020608 | TMC7 |
| AMEX60DDU001029540 | AMEX60DDU001029540 |
| AMEX60DDU001021104 | AMEX60DDU001021104 |
| AMEX60DD047216 | AMEX60DD047216 |
| AMEX60DD040951 | LOC106733090[nr] |
| AMEX60DD017772 | SLC12A4 |
| AMEX60DD015045 | LOC114642772[nr]\|CARTPT[hs] |
| AMEX60DDU001009408 | AMEX60DDU001009408 |
| AMEX60DD009960 | AAES_81645[nr]\|SPOP[hs] |
| AMEX60DD018323 | DDX59 |
| AMEX60DD032119 | AMEX60DD032119 |
| AMEX60DDU001033276 | AMEX60DDU001033276 |
| AMEX60DD012209 | NPAS3 |
| AMEX60DD036255 | LOC104624480[nr]\|ITPKB[hs] |
| AMEX60DD009034 | AMEX60DD009034 |
| AMEX60DD033005 | FAM228B[nr] |
| AMEX60DD001683 | D9C73_028081[nr] |
| AMEX60DD007869 | LOC114595135[nr]\|ZNF208[hs] |
| AMEX60DDU001027330 | FAM32A |
| AMEX60DDU001011725 | AMEX60DDU001011725 |
| AMEX60DD034746 | VIP |
| AMEX60DDU001022544 | AMEX60DDU001022544 |
| AMEX60DDU001036872 | AMEX60DDU001036872 |
| AMEX60DDU001029344 | ORF2P[nr] |
| AMEX60DD019618 | CC2D1B |
| AMEX60DD015882 | LOC115476040[nr] |
| AMEX60DDU001012924 | AMEX60DDU001012924 |
| AMEX60DD014349 | GIPC3 |
| AMEX60DD002157 | RHBDD1 |
| AMEX60DDU001013789 | LOC107374453[nr] |
| AMEX60DD024568 | LOC115479531[nr]\|ZFYVE1[hs] |
| AMEX60DD026027 | SETD2 |
| AMEX60DDU001021413 | AMEX60DDU001021413 |
| AMEX60DD021620 | LOC114645567[nr] |
| AMEX60DD032302 | AMEX60DD032302 |
| AMEX60DD052585 | AMEX60DD052585 |
| AMEX60DD036054 | LPGAT1 |
| AMEX60DD049229 | AMEX60DD049229 |
| AMEX60DD007299 | SSH3[nr]\|SSH1[hs] |
| AMEX60DD054676 | PPM1E |
| AMEX60DDU001010497 | AMEX60DDU001010497 |

| | |
|---|---|
| AMEX60DD054772 | TTC19 |
| AMEX60DDU001016360 | AMEX60DDU001016360 |
| AMEX60DD017489 | LOC103170203[nr] |
| AMEX60DD048985 | LOC102358164[nr]\|RAB33B[hs] |
| AMEX60DD048635 | XK |
| AMEX60DDU001039129 | UY3_00081[nr] |
| AMEX60DDU001040570 | AMEX60DDU001040570 |
| AMEX60DD007352 | SLC43A1 |
| AMEX60DDU001025137 | LOC115084588[nr] |
| AMEX60DD001617 | AMEX60DD001617 |
| AMEX60DDU001029220 | E1301_TTI003913[nr] |
| AMEX60DD052200 | COMTD1 |
| AMEX60DDU001033574 | PARPI_0026573[nr] |
| AMEX60DD051018 | AMEX60DD051018 |
| AMEX60DDU001006529 | AMEX60DDU001006529 |
| AMEX60DD000749 | LOC104314052[nr]\|SVOP[hs] |
| AMEX60DD022969 | LOC114595135[nr] |
| AMEX60DDU001010642 | AMEX60DDU001010642 |
| AMEX60DDU001032490 | AMEX60DDU001032490 |
| AMEX60DDU001031111 | AMEX60DDU001031111 |
| AMEX60DD020417 | LOC104480282[nr]\|MAPK8IP3[hs] |
| AMEX60DD033253 | RRM2[hs] |
| AMEX60DDU001039113 | AMEX60DDU001039113 |
| AMEX60DD017267 | AMEX60DD017267 |
| AMEX60DDU001031131 | SLC9B2.S[nr]\|SLC9B2[hs] |
| AMEX60DD025304 | NUP133[nr]\|ACTC1[hs] |
| AMEX60DD045083 | SFRP2 |
| AMEX60DD006307 | ZNF277 |
| AMEX60DD010429 | AMEX60DD010429 |
| AMEX60DDU001028766 | AMEX60DDU001028766 |
| AMEX60DD045506 | AMEX60DD045506 |
| AMEX60DDU001001982 | AMEX60DDU001001982 |
| AMEX60DD002303 | CIB84_006855[nr]\|SRPRB[hs] |
| AMEX60DD032084 | AMEX60DD032084 |
| AMEX60DDU001003011 | AMEX60DDU001003011 |
| AMEX60DD018348 | AMEX60DD018348 |
| AMEX60DD023351 | AMEX60DD023351 |
| AMEX60DDU001002641 | AMEX60DDU001002641 |
| AMEX60DDU001038816 | LOC102461666[nr] |
| AMEX60DDU001017077 | AMEX60DDU001017077 |
| AMEX60DDU001002534 | AMEX60DDU001002534 |
| AMEX60DD014072 | ARRDC2 |
| AMEX60DD005878 | AMEX60DD005878 |
| AMEX60DDU001014652 | AMEX60DDU001014652 |
| AMEX60DD053395 | OAT[hs] |

| | |
|---|---|
| AMEX60DDU001031242 | LOC107758771[nr] |
| AMEX60DDU001036536 | AMEX60DDU001036536 |
| AMEX60DD045410 | UFSP2 |
| AMEX60DD006574 | PARP11 |
| AMEX60DD016816 | LOC496091[nr]\|RTL1[hs] |
| AMEX60DD006859 | LOC111565595[nr] |
| AMEX60DD008295 | ARID2 |
| AMEX60DDU001026263 | PARPI_0030662[nr] |
| AMEX60DDU001011940 | AMEX60DDU001011940 |
| AMEX60DD009131 | LOC115481999[nr] |
| AMEX60DD034521 | GNPAT |
| AMEX60DD039071 | AMEX60DD039071 |
| AMEX60DD007712 | AMEX60DD007712 |
| AMEX60DD047438 | AMEX60DD047438 |
| AMEX60DD055926 | AMEX60DD055926 |
| AMEX60DDU001022004 | LOC112842973[nr] |
| AMEX60DD041805 | NARS1 |
| AMEX60DD028267 | LOC102365546[nr]\|PRF1[hs] |
| AMEX60DDU001001968 | AMEX60DDU001001968 |
| AMEX60DDU001025966 | LOC114595149[nr] |
| AMEX60DDU001002079 | LOC113052382[nr] |
| AMEX60DDU001009010 | LOC115088534[nr]\|HARBI1[hs] |
| AMEX60DD023092 | LOC103281413[nr] |
| AMEX60DD011484 | ATG14 |
| AMEX60DD032478 | LOC108803380[nr]\|ZNF300[hs] |
| AMEX60DD028826 | NDFIP1 |
| AMEX60DD018379 | LOC115099900[nr]\|FMO2[hs] |
| AMEX60DD050784 | AMEX60DD050784 |
| AMEX60DDU001036061 | AMEX60DDU001036061 |
| AMEX60DDU001008852 | AMEX60DDU001008852 |
| AMEX60DD016439 | LOC114793095[nr]\|ZNF91[hs] |
| AMEX60DD021451 | PARN |
| AMEX60DDU001009543 | LOC106538964[nr] |
| AMEX60DDU001023723 | Y1Q_0009260[nr]\|TMEM161B[hs] |
| AMEX60DDU001009663 | TMEM131 |
| AMEX60DD044529 | AMEX60DD044529 |
| AMEX60DD028126 | AMEX60DD028126 |
| AMEX60DDU001001959 | AMEX60DDU001001959 |
| AMEX60DD041206 | LOC103281476[nr]\|ZNF84[hs] |
| AMEX60DD048200 | DHRSX[nr] |
| AMEX60DD009549 | LOC114028799[nr]\|MDP1[hs] |
| AMEX60DDU001002585 | FA2H |
| AMEX60DDU001024784 | LOC108262910[nr]\|TMEM161B[hs] |
| AMEX60DD011060 | AMEX60DD011060 |
| AMEX60DD027770 | AMEX60DD027770 |

| | |
|---|---|
| AMEX60DD036653 | PRPF40A |
| AMEX60DDU001028097 | AMEX60DDU001028097 |
| AMEX60DD033478 | HMGCLL1 |
| AMEX60DDU001011937 | AMEX60DDU001011937 |
| AMEX60DDU001010097 | LOC103366596[nr] |
| AMEX60DD027212 | ASXL1 |
| AMEX60DD045940 | SORCS2 |
| AMEX60DD022820 | SCRN1 |
| AMEX60DD030811 | DR999_PMT16152[nr]\|UBE2O[hs] |
| AMEX60DDU001037830 | AMEX60DDU001037830 |
| AMEX60DDU001010246 | AMEX60DDU001010246 |
| AMEX60DD045878 | LYAR |
| AMEX60DDU001030091 | AMEX60DDU001030091 |
| AMEX60DDU001041464 | AMEX60DDU001041464 |
| AMEX60DD042672 | PPIP5K2 |
| AMEX60DD029570 | AMEX60DD029570 |
| AMEX60DD031848 | LOC115466075[nr] |
| AMEX60DDU001038753 | AMEX60DDU001038753 |
| AMEX60DD050308 | AMEX60DD050308 |
| AMEX60DD025928 | SHMT1 |
| AMEX60DD038116 | AMEX60DD038116 |
| AMEX60DD019192 | VAV3 |
| AMEX60DDU001026589 | AMEX60DDU001026589 |
| AMEX60DDU001024267 | LOC102462795[nr] |
| AMEX60DDU001026916 | AMEX60DDU001026916 |
| AMEX60DD033845 | USP45 |
| AMEX60DDU001017562 | AMEX60DDU001017562 |
| AMEX60DD049273 | AMEX60DD049273 |
| AMEX60DD054618 | AMEX60DD054618 |
| AMEX60DDU001006861 | AMEX60DDU001006861 |
| AMEX60DDU001002914 | LOC101944505[nr] |
| AMEX60DD032145 | DCAF15 |
| AMEX60DDU001003253 | AMEX60DDU001003253 |
| AMEX60DDU001011022 | AMEX60DDU001011022 |
| AMEX60DDU001028201 | AMEX60DDU001028201 |
| AMEX60DD055483 | AMEX60DD055483 |
| AMEX60DDU001039952 | AMEX60DDU001039952 |
| AMEX60DDU001019442 | AMEX60DDU001019442 |
| AMEX60DD051468 | LOC115370481[nr]\|HARBI1[hs] |
| AMEX60DD044815 | LARP1B[nr]\|LARP1[hs] |
| AMEX60DD053950 | ZPR1 |
| AMEX60DDU001002740 | AMEX60DDU001002740 |
| AMEX60DDU001011268 | AMEX60DDU001011268 |
| AMEX60DDU001023402 | AMEX60DDU001023402 |
| AMEX60DDU001029737 | AMEX60DDU001029737 |

| | |
|---|---|
| AMEX60DDU001034634 | AMEX60DDU001034634 |
| AMEX60DDU001023899 | AMEX60DDU001023899 |
| AMEX60DDU001039628 | D9C73_028124[nr] |
| AMEX60DD012479 | LOC101950853[nr]\|ZKSCAN7[hs] |
| AMEX60DDU001021169 | AMEX60DDU001021169 |
| AMEX60DDU001023683 | AMEX60DDU001023683 |
| AMEX60DD056074 | MUC13[nr] |
| AMEX60DD019579 | CPT2 |
| AMEX60DD004856 | CYB5R2.S[nr]\|CYB5R2[hs] |
| AMEX60DD004559 | DR999_PMT19035[nr]\|IFITM3[hs] |
| AMEX60DDU001026961 | AMEX60DDU001026961 |
| AMEX60DDU001005407 | AMEX60DDU001005407 |
| AMEX60DD002797 | LOC115646368[nr]\|AFAP1L2[hs] |
| AMEX60DDU001004229 | AMEX60DDU001004229 |
| AMEX60DDU001027180 | AMEX60DDU001027180 |
| AMEX60DD048411 | ASZ78_001054[nr]\|GK[hs] |
| AMEX60DDU001015516 | AMEX60DDU001015516 |
| AMEX60DDU001023060 | AMEX60DDU001023060 |
| AMEX60DDU001009193 | AMEX60DDU001009193 |
| AMEX60DDU001024165 | AMEX60DDU001024165 |
| AMEX60DD015016 | INTS3[nr] |
| AMEX60DDU001017964 | AMEX60DDU001017964 |
| AMEX60DDU001024756 | AMEX60DDU001024756 |
| AMEX60DDU001022854 | AMEX60DDU001022854 |
| AMEX60DD027313 | LOC103281815[nr]\|ERVK-9[hs] |
| AMEX60DD036544 | LOC115086658[nr]\|CUL9[hs] |
| AMEX60DDU001031475 | AMEX60DDU001031475 |
| AMEX60DDU001000067 | N338_08885[nr]\|FEZ2[hs] |
| AMEX60DDU001030541 | AMEX60DDU001030541 |
| AMEX60DDU001007804 | PARPI_0006125[nr]\|OSBPL10[hs] |
| AMEX60DD034016 | ASCC3 |
| AMEX60DD001885 | RAP2B |
| AMEX60DDU001000047 | CRIM1 |
| AMEX60DD038413 | LOC115469710[nr]\|FLJ45337[hs] |
| AMEX60DDU001038884 | AMEX60DDU001038884 |
| AMEX60DD007157 | CNTF[nr] |
| AMEX60DDU001010228 | AMEX60DDU001010228 |
| AMEX60DD016177 | ZNF3 |
| AMEX60DDU001010009 | LOC115424892[nr] |
| AMEX60DD015491 | USB1 |
| AMEX60DDU001036050 | AMEX60DDU001036050 |
| AMEX60DD055449 | LRRFIP1 |
| AMEX60DDU001018706 | AMEX60DDU001018706 |
| AMEX60DD030042 | NIPAL4[nr] |
| AMEX60DDU001032247 | LOC115088534[nr] |

| | |
|---|---|
| AMEX60DD008670 | TIMM17A |
| AMEX60DDU001004068 | AMEX60DDU001004068 |
| AMEX60DD029126 | AMEX60DD029126 |
| AMEX60DD053347 | PSTK |
| AMEX60DD022586 | ANAPL_03341[nr] |
| AMEX60DD029394 | LOC115094268[nr]\|ZNF135[hs] |
| AMEX60DDU001001405 | PARPI_0027863[nr] |
| AMEX60DDU001016153 | AMEX60DDU001016153 |
| AMEX60DDU001016963 | AMEX60DDU001016963 |
| AMEX60DD051732 | PARPI_0033688[nr] |
| AMEX60DDU001028427 | LOC107982642[nr] |
| AMEX60DD008674 | SHISA4 |
| AMEX60DD048343 | LOC111947684[nr]\|RTL1[hs] |
| AMEX60DD022019 | AMEX60DD022019 |
| AMEX60DDU001033982 | AMEX60DDU001033982 |
| AMEX60DDU001036717 | AMEX60DDU001036717 |
| AMEX60DD039992 | PMP2[nr] |
| AMEX60DD044021 | TSPAN5 |
| AMEX60DD020162 | LOC103281476[nr]\|ZNF84[hs] |
| AMEX60DDU001005248 | AMEX60DDU001005248 |
| AMEX60DDU001009142 | AMEX60DDU001009142 |
| AMEX60DD042827 | DMXL1 |
| AMEX60DDU001007494 | AMEX60DDU001007494 |
| AMEX60DD046088 | AMEX60DD046088 |
| AMEX60DD026494 | LOC115466447[nr]\|ZNF664[hs] |
| AMEX60DDU001016609 | AMEX60DDU001016609 |
| AMEX60DDU001041683 | AMEX60DDU001041683 |
| AMEX60DD043281 | AMEX60DD043281 |
| AMEX60DD049712 | CLNS1A |
| AMEX60DD049242 | FRY |
| AMEX60DD015933 | AMEX60DD015933 |
| AMEX60DD010031 | CAVIN1 |
| AMEX60DD032053 | MAN2B1 |
| AMEX60DDU001007939 | AMEX60DDU001007939 |
| AMEX60DD037315 | EOLA1[nr] |
| AMEX60DDU001028086 | AMEX60DDU001028086 |
| AMEX60DD011717 | NEMF |
| AMEX60DD006276 | AMEX60DD006276 |
| AMEX60DDU001019529 | AMEX60DDU001019529 |
| AMEX60DDU001019054 | AMEX60DDU001019054 |
| AMEX60DD042356 | AMEX60DD042356 |
| AMEX60DD013132 | AMEX60DD013132 |
| AMEX60DD010300 | PPP1R1B[nr]\|DARPP32[hs] |
| AMEX60DD050245 | PIP5KL1 |
| AMEX60DD009120 | AMEX60DD009120 |

| | |
|---|---|
| AMEX60DDU001028155 | AMEX60DDU001028155 |
| AMEX60DDU001028425 | LOC108797640[nr] |
| AMEX60DDU001033406 | LOC102461666[nr] |
| AMEX60DD045857 | AMEX60DD045857 |
| AMEX60DD020728 | LOC115475844[nr]\|TEKT4[hs] |
| AMEX60DDU001034524 | LOC112547415[nr] |
| AMEX60DD036184 | TP53BP2 |
| AMEX60DD026344 | LOC100559048[nr]\|A2M[hs] |
| AMEX60DDU001022080 | AMEX60DDU001022080 |
| AMEX60DD005405 | AMEX60DD005405 |
| AMEX60DD041409 | AVD[nr] |
| AMEX60DD014577 | RPL36 |
| AMEX60DDU001022370 | D4764_21G0002310[nr] |
| AMEX60DD024168 | AMEX60DD024168 |
| AMEX60DDU001013801 | LOC115080906[nr] |
| AMEX60DDU001006089 | AMEX60DDU001006089 |
| AMEX60DD047311 | DV515_00017576[nr]\|PAXBP1[hs] |
| AMEX60DDU001009239 | AMEX60DDU001009239 |
| AMEX60DD019617 | AMEX60DD019617 |
| AMEX60DD041963 | RPL37 |
| AMEX60DDU001037946 | AMEX60DDU001037946 |
| AMEX60DD036035 | AMEX60DD036035 |
| AMEX60DD054462 | DTX2[hs] |
| AMEX60DD000044 | TMEM132B |
| AMEX60DD032464 | ZNF300[nr]\|ZNF568[hs] |
| AMEX60DD005114 | EOD39_3988[nr]\|FJX1[hs] |
| AMEX60DD047291 | TMEM50B |
| AMEX60DD023055 | LOC108803380[nr]\|ZNF84[hs] |
| AMEX60DD016740 | LOC115470865[nr]\|CES5A[hs] |
| AMEX60DD001427 | AMEX60DD001427 |
| AMEX60DD015337 | AMEX60DD015337 |
| AMEX60DD019483 | AMEX60DD019483 |
| AMEX60DD053993 | REXO2[nr] |
| AMEX60DDU001016703 | AMEX60DDU001016703 |
| AMEX60DDU001003078 | AMEX60DDU001003078 |
| AMEX60DDU001026350 | AMEX60DDU001026350 |
| AMEX60DD001569 | TNIK |
| AMEX60DD024413 | LOC102936453[nr]\|ZBED1[hs] |
| AMEX60DDU001021534 | LOC112545154[nr] |
| AMEX60DDU001008096 | LOC115361035[nr] |
| AMEX60DD005813 | PNRC2 |
| AMEX60DDU001001646 | OJAV_G00086260[nr] |
| AMEX60DD038569 | KIAA0319 |
| AMEX60DD050001 | AMEX60DD050001 |
| AMEX60DDU001022274 | AMEX60DDU001022274 |

| | |
| --- | --- |
| AMEX60DD039474 | LOC115466344[nr]\|TRIM39[hs] |
| AMEX60DD025245 | MAP4K2 |
| AMEX60DD025138 | BRMS1[nr]\|BRMS1L[hs] |
| AMEX60DDU001038068 | AMEX60DDU001038068 |
| AMEX60DDU001021124 | AMEX60DDU001021124 |
| AMEX60DDU001035804 | AMEX60DDU001035804 |
| AMEX60DD050271 | URM1 |
| AMEX60DDU001023517 | AMEX60DDU001023517 |
| AMEX60DDU001001171 | LOC115418094[nr]\|ERVW-1[hs] |
| AMEX60DD034981 | TFB1M |
| AMEX60DD011019 | PPP1R36 |
| AMEX60DD022109 | TRDMT1 |
| AMEX60DDU001023562 | AMEX60DDU001023562 |
| AMEX60DDU001037169 | AMEX60DDU001037169 |
| AMEX60DD018794 | AGL |
| AMEX60DDU001023962 | AMEX60DDU001023962 |
| AMEX60DD034505 | LOC113406115[nr]\|LOC105373926[hs] |
| AMEX60DDU001015300 | AMEX60DDU001015300 |
| AMEX60DDU001027152 | AMEX60DDU001027152 |
| AMEX60DD025688 | LOC114595149[nr] |
| AMEX60DDU001024918 | AMEX60DDU001024918 |
| AMEX60DD046226 | GFRA4[nr]\|GFRA1[hs] |
| AMEX60DD033439 | AGPAT5 |
| AMEX60DD037421 | LOC113837993[nr] |
| AMEX60DD032927 | ENPP5 |
| AMEX60DDU001002524 | AMEX60DDU001002524 |
| AMEX60DD027081 | ARFRP1 |
| AMEX60DDU001025433 | AMEX60DDU001025433 |
| AMEX60DDU001015281 | AMEX60DDU001015281 |
| AMEX60DDU001005511 | AMEX60DDU001005511 |
| AMEX60DDU001005713 | AMEX60DDU001005713 |
| AMEX60DDU001006226 | D4764_15G0009230[nr] |
| AMEX60DDU001023388 | LOC112545658[nr] |
| AMEX60DD054736 | AMEX60DD054736 |
| AMEX60DD047093 | GTPBP8 |
| AMEX60DDU001038819 | AMEX60DDU001038819 |
| AMEX60DDU001026100 | AMEX60DDU001026100 |
| AMEX60DDU001026974 | AMEX60DDU001026974 |
| AMEX60DDU001030892 | AMEX60DDU001030892 |
| AMEX60DDU001000860 | AMEX60DDU001000860 |
| AMEX60DDU001023420 | AMEX60DDU001023420 |
| AMEX60DDU001015532 | AMEX60DDU001015532 |
| AMEX60DD012293 | KATNBL1 |
| AMEX60DD054794 | AMEX60DD054794 |
| AMEX60DD009223 | AMEX60DD009223 |

| | |
| --- | --- |
| AMEX60DDU001004463 | AMEX60DDU001004463 |
| AMEX60DDU001016022 | LOC102461666[nr] |
| AMEX60DD034650 | AKAP7 |
| AMEX60DD052700 | DPYSL2[hs] |
| AMEX60DDU001033465 | AMEX60DDU001033465 |
| AMEX60DD032801 | MSRA |
| AMEX60DDU001034618 | AMEX60DDU001034618 |
| AMEX60DD005631 | LOC115100567[nr]\|UMOD[hs] |
| AMEX60DDU001017057 | AMEX60DDU001017057 |
| AMEX60DDU001020663 | AMEX60DDU001020663 |
| AMEX60DD012529 | AMEX60DD012529 |
| AMEX60DD008599 | CACNA1S |
| AMEX60DDU001032249 | AMEX60DDU001032249 |
| AMEX60DDU001037047 | D4764_20G0003880[nr] |
| AMEX60DDU001010490 | MONAX_5E024497[nr]\|SLC22A15[hs] |
| AMEX60DD034989 | SCAF8 |
| AMEX60DDU001036380 | AMEX60DDU001036380 |
| AMEX60DDU001014016 | LOC109200410[nr]\|LOC105373926[hs] |
| AMEX60DD005769 | LOC115480681[nr]\|MGST3[hs] |
| AMEX60DDU001021945 | LOC106702273[nr]\|ENV[hs] |
| AMEX60DD054578 | PITPNM3.S[nr]\|PITPNM3[hs] |
| AMEX60DDU001016871 | LOC106702816[nr] |
| AMEX60DDU001021634 | LOC111608691[nr] |
| AMEX60DD031058 | UTP6 |
| AMEX60DDU001030969 | ROHU_016906[nr] |
| AMEX60DD011287 | ALKBH1 |
| AMEX60DDU001021147 | AMEX60DDU001021147 |
| AMEX60DD037476 | HPRT1[nr] |
| AMEX60DDU001025626 | AMEX60DDU001025626 |
| AMEX60DD030941 | AMEX60DD030941 |
| AMEX60DD040956 | PRDM9 |
| AMEX60DDU001031217 | LOC107982642[nr] |
| AMEX60DD010026 | NAGLU |
| AMEX60DD047913 | AMEX60DD047913 |
| AMEX60DD031252 | LOC115472577[nr]\|SLC39A11[hs] |
| AMEX60DD041730 | CUNH18ORF32[nr]\|C18ORF32[hs] |
| AMEX60DDU001017821 | AMEX60DDU001017821 |
| AMEX60DD020113 | LOC104639959[nr]\|GLIPR1[hs] |
| AMEX60DDU001008272 | AMEX60DDU001008272 |
| AMEX60DDU001041499 | AMEX60DDU001041499 |
| AMEX60DD019322 | SLC35D1 |
| AMEX60DDU001041333 | LOC101944505[nr] |
| AMEX60DD013339 | LOC102353597[nr]\|CASR[hs] |
| AMEX60DD009844 | ACBD4 |
| AMEX60DD041191 | ZFP37[nr]\|ZNF717[hs] |

| | |
| --- | --- |
| AMEX60DD042476 | DHFR |
| AMEX60DDU001015773 | AMEX60DDU001015773 |
| AMEX60DDU001007368 | LOC106096529[nr] |
| AMEX60DD051039 | TMEM203 |
| AMEX60DDU001006907 | AMEX60DDU001006907 |
| AMEX60DDU001021004 | AMEX60DDU001021004 |
| AMEX60DDU001036194 | LOC112114589[nr]\|DCLRE1B[hs] |
| AMEX60DD025498 | HSD17B10 |
| AMEX60DDU001026787 | AMEX60DDU001026787 |
| AMEX60DD053084 | MXI1 |
| AMEX60DDU001013727 | AMEX60DDU001013727 |
| AMEX60DD027122 | NSFL1C |
| AMEX60DD014185 | AMEX60DD014185 |
| AMEX60DD014372 | AMEX60DD014372 |
| AMEX60DD028492 | AMEX60DD028492 |
| AMEX60DD019559 | LOC103609478[nr]\|NDC1[hs] |
| AMEX60DDU001000777 | AMEX60DDU001000777.1 |
| AMEX60DD015207 | LOC105357518[nr]\|RTL1[hs] |
| AMEX60DDU001032755 | PARPI_0008250[nr] |
| AMEX60DD018738 | ZBTB41 |
| AMEX60DD022482 | ARL4A |
| AMEX60DDU001005053 | AMEX60DDU001005053 |
| AMEX60DD047280 | LOC106702552[nr] |
| AMEX60DD038114 | COA1.L[nr]\|COA1[hs] |
| AMEX60DD048357 | LOC110070212[nr]\|ZNF583[hs] |
| AMEX60DD033829 | AKIRIN2 |
| AMEX60DDU001001324 | LOC115460730[nr] |
| AMEX60DD000243 | SH_R122_JSM5CED3F[nr] |
| AMEX60DD019600 | LOC115472251[nr]\|COA7[hs] |
| AMEX60DD001925 | EIF2A[nr] |
| AMEX60DD026261 | AMEX60DD026261 |
| AMEX60DDU001028462 | AMEX60DDU001028462 |
| AMEX60DD026262 | LOC115075708[nr] |
| AMEX60DD027117 | LOC101361888[nr]\|STK35[hs] |
| AMEX60DD000952 | CASTOR1[nr] |
| AMEX60DD031687 | LOC114592859[nr] |
| AMEX60DD029903 | WDR61[nr] |
| AMEX60DD042304 | TENT2 |
| AMEX60DD053949 | AMEX60DD053949 |
| AMEX60DD017986 | LOC115475535[nr]\|PINLYP[hs] |
| AMEX60DDU001020003 | AMEX60DDU001020003 |
| AMEX60DD050334 | AMEX60DD050334 |
| AMEX60DDU001000845 | AMEX60DDU001000845 |
| AMEX60DD044900 | LOC101358963[nr] |
| AMEX60DDU001026980 | AMEX60DDU001026980 |

| | |
|---|---|
| AMEX60DD054497 | RPLP2[nr] |
| AMEX60DD034923 | LOC115361035[nr] |
| AMEX60DD048424 | LOC115388170[nr] |
| AMEX60DD043380 | PLIN2 |
| AMEX60DDU001030637 | LOC115370421[nr] |
| AMEX60DDU001003810 | AMEX60DDU001003810 |
| AMEX60DD021182 | AMEX60DD021182 |
| AMEX60DD024274 | ECH1 |
| AMEX60DDU001009462 | N301_08835[nr] |
| AMEX60DD031715 | PTGER1[nr]\|PTGFR[hs] |
| AMEX60DD025627 | LOC115095801[nr] |
| AMEX60DD030012 | AMEX60DD030012 |
| AMEX60DDU001022790 | AMEX60DDU001022790 |
| AMEX60DD046536 | PRDM9[nr]\|ZNF432[hs] |
| AMEX60DD008732 | ITPR3 |
| AMEX60DDU001012264 | AMEX60DDU001012264 |
| AMEX60DD020053 | ELOVL1.L[nr]\|ELOVL1[hs] |
| AMEX60DD013517 | FAM174C |
| AMEX60DD008497 | AMEX60DD008497 |
| AMEX60DD027002 | AMEX60DD027002 |
| AMEX60DDU001030500 | AMEX60DDU001030500 |
| AMEX60DDU001022707 | LOC102461666[nr] |
| AMEX60DDU001023525 | AMEX60DDU001023525 |
| AMEX60DD017856 | AMEX60DD017856 |
| AMEX60DD030908 | ARMC7 |
| AMEX60DDU001020608 | AMEX60DDU001020608 |
| AMEX60DD019025 | LPAR3 |
| AMEX60DDU001004398 | AMEX60DDU001004398 |
| AMEX60DD011911 | NUSAP1 |
| AMEX60DDU001003159 | AMEX60DDU001003159 |
| AMEX60DD008110 | PARPI_0028713[nr] |
| AMEX60DD032095 | AMEX60DD032095 |
| AMEX60DDU001015835 | LOC115571664[nr] |
| AMEX60DDU001035936 | AMEX60DDU001035936 |
| AMEX60DD021266 | CRYM.L[nr] |
| AMEX60DD005334 | LOC100130764[hs] |
| AMEX60DDU001026991 | AMEX60DDU001026991 |
| AMEX60DD000388 | COMT.S[nr] |
| AMEX60DD053474 | LOC115074374[nr] |
| AMEX60DD000257 | SLC25A1 |
| AMEX60DDU001006271 | AMEX60DDU001006271 |
| AMEX60DDU001012916 | AMEX60DDU001012916 |
| AMEX60DDU001001252 | AMEX60DDU001001252 |
| AMEX60DDU001038306 | AMEX60DDU001038306 |
| AMEX60DD055591 | LOC113032565[nr]\|GIN1[hs] |

| | |
| --- | --- |
| AMEX60DDU001026055 | AMEX60DDU001026055 |
| AMEX60DDU001013843 | AMEX60DDU001013843 |
| AMEX60DD000615 | VPS33A |
| AMEX60DDU001036825 | LOC112547415[nr] |
| AMEX60DD054219 | LOC115456478[nr]\|CCL3L1[hs] |
| AMEX60DDU001034363 | AMEX60DDU001034363 |
| AMEX60DDU001007089 | USP16 |
| AMEX60DD050610 | GSN |
| AMEX60DD023536 | AMEX60DD023536 |
| AMEX60DD025069 | ZNRD2 |
| AMEX60DD056255 | LOC115093416[nr]\|TIGD6[hs] |
| AMEX60DDU001033733 | LOC111836348[nr] |
| AMEX60DDU001016540 | ROHU_026682[nr] |
| AMEX60DDU001002657 | LOC106514468[nr] |
| AMEX60DD054331 | H671_4G11489[nr]\|GALNT17[hs] |
| AMEX60DD047339 | AMEX60DD047339 |
| AMEX60DD043666 | RUFY3 |
| AMEX60DD007709 | DPX16_13477[nr] |
| AMEX60DDU001022499 | AMEX60DDU001022499 |
| AMEX60DDU001018552 | AMEX60DDU001018552 |
| AMEX60DDU001018974 | AMEX60DDU001018974 |
| AMEX60DD018359 | PRRC2C |
| AMEX60DDU001009089 | LOC106733090[nr] |
| AMEX60DDU001037041 | AMEX60DDU001037041 |
| AMEX60DD032448 | AMEX60DD032448 |
| AMEX60DD000104 | LOC104281150[nr]\|SFSWAP[hs] |
| AMEX60DD039724 | IRF9[nr]\|IRF8[hs] |
| AMEX60DD012601 | SPEN[nr] |
| AMEX60DD042357 | AMEX60DD042357 |
| AMEX60DD046614 | LOC101945713[nr]\|ZNF160[hs] |
| AMEX60DDU001022826 | AMEX60DDU001022826 |
| AMEX60DD012294 | EMC7[hs] |
| AMEX60DD028209 | AMEX60DD028209 |
| AMEX60DD041103 | AMEX60DD041103 |
| AMEX60DDU001028897 | AMEX60DDU001028897 |
| AMEX60DDU001010858 | DHX36.S[nr] |
| AMEX60DDU001029337 | AMEX60DDU001029337 |
| AMEX60DDU001013687 | AMEX60DDU001013687 |
| AMEX60DDU001039425 | AMEX60DDU001039425 |
| AMEX60DD008804 | AMEX60DD008804 |
| AMEX60DD043678 | SDAD1 |
| AMEX60DDU001015959 | AMEX60DDU001015959 |
| AMEX60DD021315 | MINDY4 |
| AMEX60DDU001034189 | LOC112844208[nr] |
| AMEX60DDU001010125 | AMEX60DDU001010125 |

| | |
|---|---|
| AMEX60DD006397 | NAPEPLD |
| AMEX60DDU001038314 | AMEX60DDU001038314 |
| AMEX60DD041152 | AMEX60DD041152 |
| AMEX60DDU001027660 | AMEX60DDU001027660 |
| AMEX60DDU001009472 | AMEX60DDU001009472 |
| AMEX60DD056297 | CDK5R2.L[nr]\|CDK5R2[hs] |
| AMEX60DD028613 | MAFB |
| AMEX60DDU001002961 | PARPI_0027357[nr] |
| AMEX60DDU001037356 | AMEX60DDU001037356 |
| AMEX60DDU001040588 | AMEX60DDU001040588 |
| AMEX60DDU001000939 | AMEX60DDU001000939 |
| AMEX60DDU001007663 | AMEX60DDU001007663 |
| AMEX60DD014370 | UNC13A |
| AMEX60DDU001014981 | AMEX60DDU001014981 |
| AMEX60DD018510 | AMEX60DD018510 |
| AMEX60DD024256 | IP6K1 |
| AMEX60DDU001040227 | AMEX60DDU001040227 |
| AMEX60DDU001038062 | HGFAC[nr] |
| AMEX60DDU001012078 | AMEX60DDU001012078 |
| AMEX60DD025400 | ROM1[nr]\|PRPH2[hs] |
| AMEX60DDU001020880 | AMEX60DDU001020880 |
| AMEX60DDU001028194 | LOC104935452[nr] |
| AMEX60DDU001008947 | AMEX60DDU001008947 |
| AMEX60DDU001023672 | AMEX60DDU001023672 |
| AMEX60DD008117 | ANKRD16 |
| AMEX60DDU001041996 | AMEX60DDU001041996 |
| AMEX60DDU001014773 | AMEX60DDU001014773 |
| AMEX60DDU001035117 | AMEX60DDU001035117 |
| AMEX60DDU001006660 | AMEX60DDU001006660 |
| AMEX60DDU001001850 | AMEX60DDU001001850 |
| AMEX60DDU001032898 | AMEX60DDU001032898 |
| AMEX60DD018809 | COL11A1 |
| AMEX60DDU001023371 | AMEX60DDU001023371 |
| AMEX60DDU001039281 | AMEX60DDU001039281 |
| AMEX60DD045999 | TNIP2[nr] |
| AMEX60DDU001036914 | AMEX60DDU001036914 |
| AMEX60DDU001009782 | AMEX60DDU001009782 |
| AMEX60DDU001009194 | AMEX60DDU001009194 |
| AMEX60DD037002 | YIPF6 |
| AMEX60DD007527 | TRMU |
| AMEX60DD006286 | DV515_00007573[nr] |
| AMEX60DD011555 | VPS18 |
| AMEX60DD004428 | AMEX60DD004428 |
| AMEX60DDU001036727 | AMEX60DDU001036727 |
| AMEX60DDU001010668 | AMEX60DDU001010668 |

| | |
| --- | --- |
| AMEX60DD054218 | LOC112989614[nr]\|CCL3L1[hs] |
| AMEX60DD020233 | PGAP6 |
| AMEX60DD039563 | KCTD1 |
| AMEX60DDU001028239 | AMEX60DDU001028239 |
| AMEX60DDU001009672 | AMEX60DDU001009672 |
| AMEX60DDU001005910 | LOC115097463[nr] |
| AMEX60DDU001014428 | AMEX60DDU001014428 |
| AMEX60DDU001019771 | AMEX60DDU001019771 |
| AMEX60DD003942 | SNUPN |
| AMEX60DD055373 | UNC80[hs] |
| AMEX60DDU001009617 | LOC109047699[nr]\|HARBI1[hs] |
| AMEX60DDU001021350 | AMEX60DDU001021350 |
| AMEX60DD009574 | PCK2 |
| AMEX60DDU001021537 | BBIP1[nr] |
| AMEX60DDU001021715 | AMEX60DDU001021715 |
| AMEX60DD004180 | AEN[nr] |
| AMEX60DD013501 | DAZAP1 |
| AMEX60DD015923 | AMEX60DD015923 |
| AMEX60DD049641 | PICALM |
| AMEX60DD021669 | AMEX60DD021669 |
| AMEX60DD014619 | LOC110595786[nr]\|SLC12A2[hs] |
| AMEX60DDU001010425 | AMEX60DDU001010425 |
| AMEX60DD012364 | ZNF300[nr]\|ZNF510[hs] |
| AMEX60DD051964 | MMRN2 |
| AMEX60DD003051 | AMEX60DD003051 |
| AMEX60DD035598 | MEIS1[hs] |
| AMEX60DDU001021491 | LOC103306367[nr]\|TMEM161B[hs] |
| AMEX60DD046893 | GATD3A[nr]\|GATD3B[hs] |
| AMEX60DDU001026874 | AMEX60DDU001026874 |
| AMEX60DD048041 | GPR45 |
| AMEX60DD018269 | ANKRD45 |
| AMEX60DDU001028494 | AMEX60DDU001028494 |
| AMEX60DDU001039224 | LOC112543511[nr] |
| AMEX60DD021145 | CYP3A43/CYP3A4[hs] |
| AMEX60DDU001037854 | LOC102461666[nr] |
| AMEX60DD042431 | FCHO2 |
| AMEX60DD000178 | LOC104614348[nr]\|GOLGA3[hs] |
| AMEX60DD014704 | LOC100491733[nr] |
| AMEX60DD016912 | PEA15 |
| AMEX60DDU001009197 | AMEX60DDU001009197 |
| AMEX60DD020121 | AMEX60DD020121 |
| AMEX60DDU001020210 | AMEX60DDU001020210 |
| AMEX60DD005913 | MAP7D1 |
| AMEX60DD016362 | LOC107296474[nr]\|RPL13A[hs] |
| AMEX60DDU001006727 | AMEX60DDU001006727 |

| | |
|---|---|
| AMEX60DD026963 | OGFR |
| AMEX60DDU001016078 | AMEX60DDU001016078 |
| AMEX60DDU001005191 | AMEX60DDU001005191 |
| AMEX60DDU001011651 | AMEX60DDU001011651 |
| AMEX60DD014347 | TBXA2R |
| AMEX60DDU001023572 | AMEX60DDU001023572 |
| AMEX60DD044798 | NOCT |
| AMEX60DD015589 | LOC115095337[nr]\|ANO10[hs] |
| AMEX60DD027616 | AMEX60DD027616 |
| AMEX60DDU001017131 | AMEX60DDU001017131 |
| AMEX60DD053188 | AMEX60DD053188 |
| AMEX60DD054981 | LOC115075497[nr]\|HARBI1[hs] |
| AMEX60DD052793 | AMEX60DD052793 |
| AMEX60DDU001033711 | AMEX60DDU001033711 |
| AMEX60DD040379 | EXT1 |
| AMEX60DDU001012236 | AMEX60DDU001012236 |
| AMEX60DD041731 | LOC103892985[nr]\|RPL17[hs] |
| AMEX60DDU001017344 | AMEX60DDU001017344 |
| AMEX60DDU001039248 | AMEX60DDU001039248 |
| AMEX60DDU001032199 | AMEX60DDU001032199 |
| AMEX60DDU001028060 | AMEX60DDU001028060 |
| AMEX60DD021506 | USP7 |
| AMEX60DDU001009797 | AMEX60DDU001009797 |
| AMEX60DD010270 | AMEX60DD010270 |
| AMEX60DDU001008935 | AMEX60DDU001008935 |
| AMEX60DDU001037508 | AMEX60DDU001037508 |
| AMEX60DD022330 | COL28A1 |
| AMEX60DDU001011774 | AMEX60DDU001011774 |
| AMEX60DDU001014591 | LOC107982642[nr] |
| AMEX60DD007093 | DR999_PMT14834[nr]\|SLC7A11[hs] |
| AMEX60DD033931 | SLC5A5[nr]\|RPL36A[hs] |
| AMEX60DDU001010145 | DDIAS[nr] |
| AMEX60DD006619 | VWF |
| AMEX60DD028816 | AMEX60DD028816 |
| AMEX60DDU001020623 | LOC115422500[nr]\|HARBI1[hs] |
| AMEX60DDU001031834 | AMEX60DDU001031834 |
| AMEX60DDU001034239 | AMEX60DDU001034239 |
| AMEX60DD014229 | MYDGF[nr] |
| AMEX60DD027983 | LOC115191655[nr] |
| AMEX60DD013782 | AMEX60DD013782 |
| AMEX60DD016770 | LOC115078218[nr]\|GLMP[hs] |
| AMEX60DD046665 | LOC101942877[nr]\|TRIM39[hs] |
| AMEX60DDU001012761 | PARPI_0017113[nr] |
| AMEX60DD015063 | XELAEV_18045817MG[nr] |
| AMEX60DDU001032146 | LOC112544649[nr] |

| | |
|---|---|
| AMEX60DD041874 | TTC23L |
| AMEX60DDU001012791 | AMEX60DDU001012791 |
| AMEX60DD001126 | AMEX60DD001126 |
| AMEX60DD052878 | HPS6 |
| AMEX60DDU001042110 | AMEX60DDU001042110 |
| AMEX60DDU001004249 | AMEX60DDU001004249 |
| AMEX60DDU001027297 | AMEX60DDU001027297 |
| AMEX60DDU001018436 | AMEX60DDU001018436 |
| AMEX60DDU001005014 | LOC114020673[nr]\|NUP85[hs] |
| AMEX60DDU001036769 | AMEX60DDU001036769 |
| AMEX60DD047360 | BACH1 |
| AMEX60DDU001014355 | UY3_04330[nr] |
| AMEX60DD051218 | CHK1[nr] |
| AMEX60DDU001024537 | AMEX60DDU001024537 |
| AMEX60DD000525 | PXN |
| AMEX60DD019654 | FAF1 |
| AMEX60DD022711 | CMTM6 |
| AMEX60DDU001001623 | AMEX60DDU001001623 |
| AMEX60DD015743 | LOC115457647[nr]\|ETHE1[hs] |
| AMEX60DD025495 | AMEX60DD025495 |
| AMEX60DD023761 | LOC102361187[nr] |
| AMEX60DDU001000858 | AB205_0100700[nr]\|NPEPL1[hs] |
| AMEX60DDU001032265 | AMEX60DDU001032265 |
| AMEX60DDU001002878 | AMEX60DDU001002878 |
| AMEX60DDU001022836 | LOC108717559[nr] |
| AMEX60DD016862 | NDUFS2 |
| AMEX60DD031264 | AMEX60DD031264 |
| AMEX60DD038064 | AOAH |
| AMEX60DD013217 | AMEX60DD013217 |
| AMEX60DD019729 | N/A |
| AMEX60DD047211 | LOC111155776[nr]\|PIGP[hs] |
| AMEX60DDU001041736 | PARPI_0022647[nr] |
| AMEX60DD015108 | LOC101949575[nr] |
| AMEX60DDU001039534 | D9C73_028124[nr] |
| AMEX60DDU001021732 | AMEX60DDU001021732 |
| AMEX60DD019932 | LOC107106186[nr]\|ZNF268[hs] |
| AMEX60DDU001021738 | LOC108698892[nr]\|TMEM161B[hs] |
| AMEX60DDU001011061 | AMEX60DDU001011061 |
| AMEX60DDU001041570 | AMEX60DDU001041570 |
| AMEX60DD026020 | AMEX60DD026020 |
| AMEX60DD029391 | LOC115458147[nr]\|ZNF501[hs] |
| AMEX60DD009082 | AMEX60DD009082 |
| AMEX60DD032375 | LOC108803380[nr]\|ZNF84[hs] |
| AMEX60DDU001040513 | AMEX60DDU001040513 |
| AMEX60DDU001010494 | AMEX60DDU001010494 |

| | |
|---|---|
| AMEX60DD023410 | AMEX60DD023410 |
| AMEX60DDU001026144 | AMEX60DDU001026144 |
| AMEX60DDU001039555 | AMEX60DDU001039555 |
| AMEX60DDU001031971 | LOC112842973[nr] |
| AMEX60DD025018 | THAP9 |
| AMEX60DD009447 | TOX4 |
| AMEX60DDU001019495 | AMEX60DDU001019495 |
| AMEX60DDU001040398 | AMEX60DDU001040398 |
| AMEX60DDU001035150 | LOC108698892[nr]\|TMEM161B[hs] |
| AMEX60DD006976 | ETV6 |
| AMEX60DD028458 | E2F1 |
| AMEX60DD018426 | LOC109625906[nr] |
| AMEX60DDU001026264 | HNRNPA1[nr] |
| AMEX60DDU001033506 | AMEX60DDU001033506 |
| AMEX60DDU001029066 | AMEX60DDU001029066 |
| AMEX60DDU001008439 | AMEX60DDU001008439 |
| AMEX60DD011985 | FANCM[nr]\|PRPF39[hs] |
| AMEX60DDU001007146 | AMEX60DDU001007146 |
| AMEX60DD025797 | AMEX60DD025797 |
| AMEX60DDU001021944 | AMEX60DDU001021944 |
| AMEX60DD034307 | LOC104312661[nr]\|SOD2[hs] |
| AMEX60DD030234 | LOC112114879[nr]\|PCDHGB5[hs] |
| AMEX60DD051725 | ALOX5 |
| AMEX60DD032676 | DGUOK |
| AMEX60DDU001004246 | AMEX60DDU001004246 |
| AMEX60DDU001032396 | DUI87_32249[nr] |
| AMEX60DD031250 | AMEX60DD031250 |
| AMEX60DDU001031555 | AMEX60DDU001031555 |
| AMEX60DDU001031224 | AMEX60DDU001031224 |
| AMEX60DDU001015441 | LOC107982642[nr] |
| AMEX60DDU001017902 | LOC105357518[nr] |
| AMEX60DD035692 | THBD |
| AMEX60DD028861 | AMEX60DD028861 |
| AMEX60DD031442 | LOC115473574[nr] |
| AMEX60DDU001000927 | AMEX60DDU001000927 |
| AMEX60DDU001005211 | AMEX60DDU001005211 |
| AMEX60DDU001036217 | GORAB |
| AMEX60DD016385 | LOC107982642[nr] |
| AMEX60DDU001025203 | AMEX60DDU001025203 |
| AMEX60DDU001002503 | AMEX60DDU001002503 |
| AMEX60DDU001037881 | LOC115426258[nr]\|HARBI1[hs] |
| AMEX60DDU001031179 | AMEX60DDU001031179 |
| AMEX60DD040067 | LOC104480981[nr]\|NECAB1[hs] |
| AMEX60DD034687 | LAMA2 |
| AMEX60DDU001034364 | LOC108704594[nr] |

| | |
| --- | --- |
| AMEX60DDU001005866 | AMEX60DDU001005866 |
| AMEX60DDU001017697 | AMEX60DDU001017697 |
| AMEX60DD046975 | AMEX60DD046975 |
| AMEX60DDU001011048 | AMEX60DDU001011048 |
| AMEX60DD008702 | RPLP2[nr] |
| AMEX60DD017973 | AMEX60DD017973 |
| AMEX60DDU001019825 | PARPI_0014716[nr] |
| AMEX60DDU001028109 | DPX16_23678[nr] |
| AMEX60DDU001027810 | AMEX60DDU001027810 |
| AMEX60DD011690 | GPR68 |
| AMEX60DDU001009880 | AMEX60DDU001009880 |
| AMEX60DD007415 | AASS[hs] |
| AMEX60DDU001017932 | AMEX60DDU001017932 |
| AMEX60DD045254 | CLCN3 |
| AMEX60DD044012 | ABCG2 |
| AMEX60DDU001040571 | AMEX60DDU001040571 |
| AMEX60DD023227 | OGG1 |
| AMEX60DD008690 | AMEX60DD008690 |
| AMEX60DD029797 | LOC115087555[nr]\|C1GALT1[hs] |
| AMEX60DDU001008486 | AMEX60DDU001008486 |
| AMEX60DD023051 | LOC103211292[nr]\|ZNF300[hs] |
| AMEX60DD047949 | CTPS2 |
| AMEX60DD033799 | HTR1E |
| AMEX60DDU001008348 | AMEX60DDU001008348 |
| AMEX60DDU001028429 | AMEX60DDU001028429 |
| AMEX60DD034409 | WTAP |
| AMEX60DDU001025645 | LOC115082671[nr]\|RTL1[hs] |
| AMEX60DDU001012049 | AMEX60DDU001012049 |
| AMEX60DDU001023916 | LOC109072652[nr] |
| AMEX60DDU001036550 | AMEX60DDU001036550 |
| AMEX60DD001033 | SDSL[nr] |
| AMEX60DDU001022697 | AMEX60DDU001022697 |
| AMEX60DDU001009841 | AMEX60DDU001009841 |
| AMEX60DD009329 | PRMT5 |
| AMEX60DD044949 | DR999_PMT00183[nr]\|RNF150[hs] |
| AMEX60DD050850 | EHMT1 |
| AMEX60DD033347 | EIPR1 |
| AMEX60DD020391 | TBC1D24.1.L[nr]\|TBC1D24[hs] |
| AMEX60DD010254 | CISD3 |
| AMEX60DD007294 | KDM2A |
| AMEX60DD004504 | AMEX60DD004504 |
| AMEX60DD050204 | LOC114789635[nr]\|ZNF160[hs] |
| AMEX60DDU001003128 | LOC106702273[nr]\|ENV[hs] |
| AMEX60DD001835 | LOC108799479[nr]\|SLC66A1[hs] |
| AMEX60DD044592 | AMEX60DD044592 |

| | |
|---|---|
| AMEX60DDU001015032 | AMEX60DDU001015032 |
| AMEX60DD006999 | TRIM24 |
| AMEX60DDU001007432 | TMEM167A |
| AMEX60DDU001028463 | AMEX60DDU001028463 |
| AMEX60DD009897 | UBTF |
| AMEX60DD025991 | DHRS7B |
| AMEX60DD000764 | UBE3B |
| AMEX60DDU001014095 | AMEX60DDU001014095 |
| AMEX60DDU001037700 | AMEX60DDU001037700 |
| AMEX60DD026264 | HB-B[nr]\|HBD[hs] |
| AMEX60DD052496 | AMEX60DD052496 |
| AMEX60DDU001042030 | AMEX60DDU001042030 |
| AMEX60DD010664 | LOC115085991[nr] |
| AMEX60DDU001024174 | LOC106706602[nr] |
| AMEX60DD052780 | CUTC |
| AMEX60DD026353 | AMEX60DD026353 |
| AMEX60DD042630 | AMEX60DD042630 |
| AMEX60DD046034 | AMEX60DD046034 |
| AMEX60DD048466 | AMEX60DD048466 |
| AMEX60DDU001002172 | POLA1[hs] |
| AMEX60DDU001017985 | AMEX60DDU001017985 |
| AMEX60DDU001010244 | AMEX60DDU001010244 |
| AMEX60DD043576 | CFAP299 |
| AMEX60DDU001041512 | AMEX60DDU001041512 |
| AMEX60DDU001004556 | AMEX60DDU001004556 |
| AMEX60DDU001024004 | HNRNPA1[nr] |
| AMEX60DDU001030092 | Y1Q_0013349[nr] |
| AMEX60DDU001010323 | LOC115080527[nr] |
| AMEX60DDU001021191 | LOC112545658[nr] |
| AMEX60DD048812 | MYCBP2 |
| AMEX60DD047368 | AMEX60DD047368 |
| AMEX60DD011289 | SNW1 |
| AMEX60DDU001040134 | AMEX60DDU001040134 |
| AMEX60DD027851 | UIMC1 |
| AMEX60DDU001032889 | AMEX60DDU001032889 |
| AMEX60DDU001024398 | LOC106702273[nr] |
| AMEX60DDU001025456 | AMEX60DDU001025456 |
| AMEX60DD007565 | BRD1 |
| AMEX60DDU001037617 | AMEX60DDU001037617 |
| AMEX60DD011492 | CNIH1 |
| AMEX60DDU001028833 | LOC112547415[nr] |
| AMEX60DD033220 | E2F6 |
| AMEX60DDU001003068 | AMEX60DDU001003068 |
| AMEX60DD009830 | AMEX60DD009830 |
| AMEX60DDU001016283 | AMEX60DDU001016283 |

| | |
|---|---|
| AMEX60DD039476 | LOC111947684[nr] |
| AMEX60DD044248 | AMEX60DD044248 |
| AMEX60DD000436 | LOC113746826[nr]\|LRRC75B[hs] |
| AMEX60DD015481 | CNGB1 |
| AMEX60DD040513 | ADCY8.S[nr]\|ADCY8[hs] |
| AMEX60DD041024 | CPSF1[nr] |
| AMEX60DDU001019763 | LOC115095888[nr] |
| AMEX60DDU001005992 | TERT[nr] |
| AMEX60DDU001004037 | LOC113746826[nr]\|RTL1[hs] |
| AMEX60DD045394 | CFAP97 |
| AMEX60DD036876 | ZNF300[nr]\|ZNF41[hs] |
| AMEX60DDU001023960 | AMEX60DDU001023960 |
| AMEX60DDU001027170 | AMEX60DDU001027170 |
| AMEX60DD000631 | BN2614_LOCUS7[nr]\|SETD1B[hs] |
| AMEX60DDU001002960 | AMEX60DDU001002960 |
| AMEX60DD001386 | N/A |
| AMEX60DD013419 | AMEX60DD013419 |
| AMEX60DD014233 | AMEX60DD014233 |
| AMEX60DDU001028601 | WDR3[nr]\|LOC100130764[hs] |
| AMEX60DDU001024401 | AMEX60DDU001024401 |
| AMEX60DD012407 | AMEX60DD012407 |
| AMEX60DD010593 | LOC106702273[nr]\|ENV[hs] |
| AMEX60DDU001021665 | PARPI_0007935[nr] |
| AMEX60DD033667 | PHIP |
| AMEX60DD041040 | LOC108873230[nr] |
| AMEX60DD049929 | AMEX60DD049929 |
| AMEX60DDU001011339 | AMEX60DDU001011339 |
| AMEX60DDU001041722 | AMEX60DDU001041722 |
| AMEX60DDU001032411 | HNRNPA1[nr] |
| AMEX60DD050718 | LOC104548662[nr]\|COL5A1[hs] |
| AMEX60DD017939 | AMEX60DD017939 |
| AMEX60DDU001008592 | AMEX60DDU001008592 |
| AMEX60DD041984 | FBXO4 |
| AMEX60DDU001009864 | AMEX60DDU001009864 |
| AMEX60DD056498 | LOC114763647[nr]\|ZNF420[hs] |
| AMEX60DD017921 | PLAUR[nr] |
| AMEX60DD048987 | AMEX60DD048987 |
| AMEX60DDU001025580 | AMEX60DDU001025580 |
| AMEX60DDU001034555 | LOC115384901[nr] |
| AMEX60DDU001013150 | AMEX60DDU001013150 |
| AMEX60DDU001041813 | AMEX60DDU001041813 |
| AMEX60DD043968 | AMEX60DD043968 |
| AMEX60DD000375 | AMEX60DD000375 |
| AMEX60DDU001005845 | AMEX60DDU001005845 |
| AMEX60DDU001003824 | BCAP29 |

| | |
|---|---|
| AMEX60DDU001007807 | AMEX60DDU001007807 |
| AMEX60DD019124 | DR999_PMT11697[nr]\|CDC7[hs] |
| AMEX60DDU001012417 | AMEX60DDU001012417 |
| AMEX60DD001668 | AMEX60DD001668 |
| AMEX60DD026268 | MSS51 |
| AMEX60DDU001025099 | AMEX60DDU001025099 |
| AMEX60DDU001034302 | AMEX60DDU001034302 |
| AMEX60DDU001002946 | AMEX60DDU001002946 |
| AMEX60DD018157 | AMEX60DD018157 |
| AMEX60DDU001008203 | LOC115080906[nr] |
| AMEX60DD042805 | LVRN |
| AMEX60DDU001034073 | AMEX60DDU001034073 |
| AMEX60DD027066 | AMEX60DD027066 |
| AMEX60DDU001027919 | LOC112545447[nr] |
| AMEX60DDU001016846 | AMEX60DDU001016846 |
| AMEX60DDU001026891 | AMEX60DDU001026891 |
| AMEX60DD038470 | LOC113094960[nr] |
| AMEX60DDU001025053 | AMEX60DDU001025053 |
| AMEX60DDU001029152 | AMEX60DDU001029152 |
| AMEX60DD021885 | THNSL1 |
| AMEX60DDU001008448 | AMEX60DDU001008448 |
| AMEX60DDU001034543 | AMEX60DDU001034543 |
| AMEX60DD021119 | TBC1D25 |
| AMEX60DDU001017266 | DR999_PMT23075[nr]\|MRM2[hs] |
| AMEX60DDU001008970 | AMEX60DDU001008970 |
| AMEX60DD043035 | CDC14B[nr]\|CDC14A[hs] |
| AMEX60DD031986 | AMEX60DD031986 |
| AMEX60DD025447 | AMEX60DD025447 |
| AMEX60DD043941 | AMEX60DD043941 |
| AMEX60DD042776 | DR999_PMT03889[nr]\|CCDC112[hs] |
| AMEX60DD053741 | DLAT |
| AMEX60DD007748 | SLC5A8 |
| AMEX60DDU001015583 | DPX16_12726[nr] |
| AMEX60DDU001032044 | AMEX60DDU001032044 |
| AMEX60DDU001023287 | AMEX60DDU001023287 |
| AMEX60DDU001003934 | LOC104556874[nr]\|CACNA1A[hs] |
| AMEX60DDU001032150 | AMEX60DDU001032150 |
| AMEX60DD045957 | TRMT44 |
| AMEX60DD010887 | AMEX60DD010887 |
| AMEX60DDU001037623 | CR1-3[nr] |
| AMEX60DD017627 | AMEX60DD017627 |
| AMEX60DD005664 | CEP85 |
| AMEX60DDU001000797 | AMEX60DDU001000797 |
| AMEX60DDU001031902 | AMEX60DDU001031902 |
| AMEX60DD004307 | PHLDA2 |

| | |
|---|---|
| AMEX60DDU001023952 | AMEX60DDU001023952 |
| AMEX60DDU001010562 | AMEX60DDU001010562 |
| AMEX60DD051658 | PPA1[hs] |
| AMEX60DDU001010573 | AMEX60DDU001010573 |
| AMEX60DDU001041895 | AMEX60DDU001041895 |
| AMEX60DDU001009215 | ENPP4 |
| AMEX60DD049907 | RRM1[hs] |
| AMEX60DDU001006841 | RTL1 |
| AMEX60DD031255 | SSTR2.L[nr]\|SSTR2[hs] |
| AMEX60DDU001022938 | AMEX60DDU001022938 |
| AMEX60DD046149 | AMEX60DD046149 |
| AMEX60DDU001041738 | AMEX60DDU001041738 |
| AMEX60DD040238 | LOC104955925[nr]\|UBR5[hs] |
| AMEX60DD056641 | LOC114789697[nr] |
| AMEX60DDU001009444 | AMEX60DDU001009444 |
| AMEX60DDU001025067 | AMEX60DDU001025067 |
| AMEX60DD040461 | RAN[nr] |
| AMEX60DDU001003418 | N/A |
| AMEX60DDU001022651 | LOC112545658[nr] |
| AMEX60DDU001034728 | AMEX60DDU001034728 |
| AMEX60DDU001026359 | AMEX60DDU001026359 |
| AMEX60DDU001029101 | AMEX60DDU001029101 |
| AMEX60DDU001039668 | ROHU_019343[nr]\|ERVI-1[hs] |
| AMEX60DD043360 | AMEX60DD043360 |
| AMEX60DDU001005306 | AMEX60DDU001005306 |
| AMEX60DDU001023229 | LOC115083494[nr] |
| AMEX60DD036860 | CGPICR_021217[nr]\|ZNF160[hs] |
| AMEX60DD054016 | LOC102939813[nr]\|ZNF737[hs] |
| AMEX60DD053725 | LOC115481940[nr] |
| AMEX60DDU001031201 | AMEX60DDU001031201 |
| AMEX60DDU001019202 | AMEX60DDU001019202 |
| AMEX60DDU001012288 | AMEX60DDU001012288 |
| AMEX60DD053136 | AMEX60DD053136 |
| AMEX60DD042955 | SPTLC1 |
| AMEX60DD031413 | CANT1 |
| AMEX60DDU001040596 | AMEX60DDU001040596 |
| AMEX60DD008962 | HSD11B1[nr] |
| AMEX60DD007031 | MTPN[nr] |
| AMEX60DD020226 | PDIA2 |
| AMEX60DD015895 | LOC115476122[nr] |
| AMEX60DDU001002110 | AMEX60DDU001002110 |
| AMEX60DDU001017192 | LOC113138288[nr] |
| AMEX60DD001754 | AMEX60DD001754 |
| AMEX60DDU001007210 | LOC112547415[nr] |
| AMEX60DD008306 | USP15 |

| | |
|---|---|
| AMEX60DD018744 | HSP90B1 |
| AMEX60DD043230 | SLC28A3 |
| AMEX60DDU001016125 | AMEX60DDU001016125 |
| AMEX60DDU001009029 | SCAPER |
| AMEX60DD044224 | FAM47E-STBD1[hs] |
| AMEX60DD000273 | IGLC1[hs] |
| AMEX60DD037326 | AMEX60DD037326 |
| AMEX60DD042596 | LOC114595149[nr] |
| AMEX60DDU001024040 | RCG51150[nr]\|SNTB2[hs] |
| AMEX60DDU001013383 | AMEX60DDU001013383 |
| AMEX60DDU001037323 | LOC115372353[nr] |
| AMEX60DDU001034467 | AMEX60DDU001034467 |
| AMEX60DD047338 | EOD39_14333[nr]\|SOD1[hs] |
| AMEX60DD009317 | AMEX60DD009317 |
| AMEX60DDU001030007 | AMEX60DDU001030007 |
| AMEX60DDU001013225 | AMEX60DDU001013225 |
| AMEX60DD017728 | CHD9 |
| AMEX60DDU001007881 | LOC112546943[nr] |
| AMEX60DDU001040982 | AMEX60DDU001040982 |
| AMEX60DD021549 | CDIP1 |
| AMEX60DD041785 | C2H18ORF54[nr]\|C18ORF54[hs] |
| AMEX60DD026143 | LOC102942499[nr]\|ZSCAN2[hs] |
| AMEX60DD046469 | AMEX60DD046469 |
| AMEX60DD045477 | LOC100336828[nr] |
| AMEX60DD047094 | GPR89B |
| AMEX60DD053865 | VPS11 |
| AMEX60DD017014 | NFAT5 |
| AMEX60DD049001 | KPNA3 |
| AMEX60DDU001005016 | LOC115355565[nr] |
| AMEX60DDU001003010 | AMEX60DDU001003010 |
| AMEX60DD002182 | LOC115478721[nr]\|PRSS16[hs] |
| AMEX60DDU001016267 | AMEX60DDU001016267 |
| AMEX60DD054869 | LOC111606692[nr] |
| AMEX60DDU001027633 | AMEX60DDU001027633 |
| AMEX60DDU001024952 | AMEX60DDU001024952 |
| AMEX60DDU001040612 | AMEX60DDU001040612 |
| AMEX60DD033029 | LOC116219103[nr] |
| AMEX60DDU001038743 | AMEX60DDU001038743 |
| AMEX60DD004156 | FANCI |
| AMEX60DD015574 | THAP11 |
| AMEX60DD006412 | FGFR1OP2 |
| AMEX60DDU001021481 | AMEX60DDU001021481 |
| AMEX60DDU001015546 | LOC107982642[nr] |
| AMEX60DD004699 | LOC113409460[nr]\|ABCC8[hs] |
| AMEX60DD029398 | LOC115474281[nr]\|ZNF875[hs] |

| | |
| --- | --- |
| AMEX60DDU001019334 | AMEX60DDU001019334 |
| AMEX60DDU001031917 | AMEX60DDU001031917 |
| AMEX60DD004713 | AMEX60DD004713 |
| AMEX60DDU001026570 | D9C73_028124[nr] |
| AMEX60DD005113 | AMEX60DD005113 |
| AMEX60DDU001023444 | LOC108800506[nr]\|GPATCH2[hs] |
| AMEX60DD050441 | TSC1 |
| AMEX60DDU001034735 | LOC115370421[nr] |
| AMEX60DDU001001986 | AMEX60DDU001001986 |
| AMEX60DDU001004165 | BLK |
| AMEX60DD003539 | SELENOS |
| AMEX60DD032120 | KHSRP |
| AMEX60DD001624 | GNB4 |
| AMEX60DDU001007217 | AMEX60DDU001007217 |
| AMEX60DDU001002311 | NAG13[hs] |
| AMEX60DD013170 | MCM7 |
| AMEX60DD024652 | AMEX60DD024652 |
| AMEX60DD052434 | MAPK8 |
| AMEX60DD001932 | PFN2 |
| AMEX60DD019950 | AMEX60DD019950 |
| AMEX60DDU001036493 | AMEX60DDU001036493 |
| AMEX60DDU001026548 | AMEX60DDU001026548 |
| AMEX60DD052634 | KIF11 |
| AMEX60DD054276 | AMEX60DD054276 |
| AMEX60DD040739 | SHARPIN |
| AMEX60DD003727 | DMXL2 |
| AMEX60DD021466 | AMEX60DD021466 |
| AMEX60DD031215 | MICOS13 |
| AMEX60DD000452 | AMEX60DD000452 |
| AMEX60DD049262 | USPL1 |
| AMEX60DD020847 | PKD1 |
| AMEX60DDU001040353 | LOC115088534[nr] |
| AMEX60DDU001005632 | AMEX60DDU001005632 |
| AMEX60DD033593 | RIMS1 |
| AMEX60DDU001006771 | LOC115090287[nr] |
| AMEX60DD000972 | AMEX60DD000972 |
| AMEX60DD028442 | RALGAPB |
| AMEX60DDU001002414 | AMEX60DDU001002414 |
| AMEX60DD038115 | LOC115460163[nr]\|COA1[hs] |
| AMEX60DD040818 | DR999_PMT18929[nr]\|SCX[hs] |
| AMEX60DD035334 | AMEX60DD035334 |
| AMEX60DDU001015326 | AMEX60DDU001015326 |
| AMEX60DDU001039165 | AMEX60DDU001039165 |
| AMEX60DD041018 | LOC114789635[nr]\|ZNF665[hs] |
| AMEX60DD037322 | TMEM185A[nr] |

| | |
| --- | --- |
| AMEX60DDU001034462 | AMEX60DDU001034462 |
| AMEX60DDU001007208 | AB205_0057160[nr]\|ROCK1[hs] |
| AMEX60DDU001021811 | AMEX60DDU001021811 |
| AMEX60DDU001021349 | AMEX60DDU001021349 |
| AMEX60DDU001023740 | AMEX60DDU001023740 |
| AMEX60DDU001030205 | AMEX60DDU001030205 |
| AMEX60DD008112 | TASOR2 |
| AMEX60DDU001031289 | AMEX60DDU001031289 |
| AMEX60DD017346 | EMP3 |
| AMEX60DD010815 | RING1[nr]\|RNF2[hs] |
| AMEX60DD003213 | MB21D2 |
| AMEX60DDU001020266 | PPP1R36.L[nr]\|PPP1R36[hs] |
| AMEX60DDU001018416 | AMEX60DDU001018416 |
| AMEX60DD036965 | AMEX60DD036965 |
| AMEX60DD032210 | AMEX60DD032210 |
| AMEX60DDU001031119 | AMEX60DDU001031119 |
| AMEX60DD047225 | AMEX60DD047225 |
| AMEX60DD047233 | CBR1.1[nr]\|CBR1[hs] |
| AMEX60DDU001015422 | AMEX60DDU001015422 |
| AMEX60DD027067 | UCKL1 |
| AMEX60DD055958 | MCM6 |
| AMEX60DDU001006682 | AMEX60DDU001006682 |
| AMEX60DD032030 | DR999_PMT16415[nr]\|MAN2B1[hs] |
| AMEX60DDU001041493 | AMEX60DDU001041493 |
| AMEX60DD053563 | AMEX60DD053563 |
| AMEX60DD015479 | AMEX60DD015479 |
| AMEX60DDU001024305 | RTL1[hs] |
| AMEX60DDU001030186 | PARPI_0024411[nr] |
| AMEX60DD043996 | HERC5 |
| AMEX60DDU001037515 | LOC108697122[nr] |
| AMEX60DDU001015833 | AMEX60DDU001015833 |
| AMEX60DD022976 | AMEX60DD022976 |
| AMEX60DDU001019625 | AMEX60DDU001019625 |
| AMEX60DD014844 | GBA |
| AMEX60DDU001013783 | AMEX60DDU001013783 |
| AMEX60DDU001001432 | AMEX60DDU001001432 |
| AMEX60DDU001026030 | AMEX60DDU001026030 |
| AMEX60DD018109 | LOC115075845[nr]\|CEACAM1[hs] |
| AMEX60DDU001037768 | LOC109111278[nr] |
| AMEX60DDU001025027 | LOC102462795[nr] |
| AMEX60DD016236 | AMEX60DD016236 |
| AMEX60DDU001019829 | AMEX60DDU001019829 |
| AMEX60DD036218 | YPEL5 |
| AMEX60DDU001015954 | AMEX60DDU001015954 |
| AMEX60DD024476 | AMEX60DD024476 |

| | |
| --- | --- |
| AMEX60DD022668 | SLC4A7 |
| AMEX60DDU001036450 | AMEX60DDU001036450 |
| AMEX60DDU001013653 | LOC102461666[nr] |
| AMEX60DD000215 | COMT[nr] |
| AMEX60DDU001035815 | AMEX60DDU001035815 |
| AMEX60DDU001023231 | AMEX60DDU001023231 |
| AMEX60DD018143 | DR999_PMT20966[nr]\|APOE[hs] |
| AMEX60DD031538 | LOC108415914[nr]\|ZNF436[hs] |
| AMEX60DD008484 | LOC115094268[nr]\|ZNF134[hs] |
| AMEX60DD031752 | LOC102461666[nr] |
| AMEX60DDU001012384 | RTL1[hs] |
| AMEX60DDU001031532 | RTL1[hs] |
| AMEX60DD015840 | AMEX60DD015840 |
| AMEX60DD015850 | AMEX60DD015850 |
| AMEX60DD018500 | AMEX60DD018500 |
| AMEX60DD041013 | AMEX60DD041013 |
| AMEX60DDU001006718 | LOC109047699[nr]\|HARBI1[hs] |
| AMEX60DD009103 | UY3_12049[nr]\|ATP2B4[hs] |
| AMEX60DDU001004141 | AMEX60DDU001004141 |
| AMEX60DD020451 | TMEM186 |
| AMEX60DDU001017295 | LOC112842973[nr] |
| AMEX60DD056449 | LOC108803380[nr]\|ZNF84[hs] |
| AMEX60DD051250 | ACAP3 |
| AMEX60DD041239 | LOC114595135[nr]\|ZNF850[hs] |
| AMEX60DD054067 | AMEX60DD054067 |
| AMEX60DD028915 | AMEX60DD028915 |
| AMEX60DD049007 | RCBTB1 |
| AMEX60DD003164 | LOC115051061[nr]\|RTP3[hs] |
| AMEX60DDU001004815 | AMEX60DDU001004815 |
| AMEX60DD036022 | UTP25 |
| AMEX60DD033734 | LOC115467294[nr] |
| AMEX60DDU001024785 | ROHU_019343[nr]\|ENV[hs] |
| AMEX60DDU001039911 | AMEX60DDU001039911 |
| AMEX60DDU001014815 | AMEX60DDU001014815 |
| AMEX60DD051499 | BN2614_LOCUS3[nr]\|KIF17[hs] |
| AMEX60DDU001026468 | BN2614_LOCUS3[nr]\|KIF17[hs] |
| AMEX60DD013038 | AMEX60DD013038 |
| AMEX60DDU001009951 | AMEX60DDU001009951 |
| AMEX60DDU001012774 | LDOC1[nr]\|RTL8B[hs] |
| AMEX60DD026334 | LOC102941811[nr]\|ZNF583[hs] |
| AMEX60DDU001014884 | AMEX60DDU001014884 |
| AMEX60DD038899 | MYO10 |
| AMEX60DD035637 | VPS54[hs] |
| AMEX60DD019320 | AMEX60DD019320 |
| AMEX60DD026915 | LSM14B |

| | |
|---|---|
| AMEX60DD022905 | PRDM9[nr]\|ZNF84[hs] |
| AMEX60DD000709 | PTPN11 |
| AMEX60DD024339 | PAF1[nr] |
| AMEX60DD045473 | UCHL1[hs] |
| AMEX60DDU001010116 | ANKRD42 |
| AMEX60DDU001029444 | AMEX60DDU001029444 |
| AMEX60DD021680 | AMEX60DD021680 |
| AMEX60DD014837 | HCN3[nr]\|HCN4[hs] |
| AMEX60DDU001031853 | AMEX60DDU001031853 |
| AMEX60DD011072 | INF2 |
| AMEX60DD052102 | PRDM2 |
| AMEX60DD025934 | DR999_PMT06451[nr]\|LLGL1[hs] |
| AMEX60DDU001023326 | AMEX60DDU001023326 |
| AMEX60DD026932 | LAMA5 |
| AMEX60DD055678 | PPP1R9A[hs] |
| AMEX60DDU001038281 | AMEX60DDU001038281 |
| AMEX60DD017411 | LOC107585294[nr] |
| AMEX60DD026082 | LOC107585294[nr] |
| AMEX60DD030427 | LOC107585294[nr] |
| AMEX60DD036095 | LOC107585294[nr] |
| AMEX60DDU001013161 | PARPI_0009075[nr] |
| AMEX60DDU001005218 | AMEX60DDU001005218 |
| AMEX60DDU001005219 | AMEX60DDU001005219 |
| AMEX60DD044697 | ANK2 |
| AMEX60DDU001029891 | AMEX60DDU001029891 |
| AMEX60DDU001030695 | AMEX60DDU001030695 |
| AMEX60DD029905 | CS[hs] |
| AMEX60DD032355 | AMEX60DD032355 |
| AMEX60DDU001039650 | LOC114552212[nr] |
| AMEX60DDU001014379 | AMEX60DDU001014379 |
| AMEX60DD037560 | E1301_TTI023775[nr] |
| AMEX60DD034413 | AMEX60DD034413 |
| AMEX60DD033291 | KIDINS220 |
| AMEX60DDU001010758 | LOC108802514[nr]\|ZNF268[hs] |
| AMEX60DD055884 | ORC4 |
| AMEX60DDU001004541 | LOC115464288[nr] |
| AMEX60DD022068 | EXOSC7 |
| AMEX60DDU001005213 | AMEX60DDU001005213 |
| AMEX60DDU001036691 | IP6K3[nr] |
| AMEX60DD018007 | AMEX60DD018007 |
| AMEX60DDU001033473 | DDI2[nr] |
| AMEX60DD020157 | AMEX60DD020157 |
| AMEX60DDU001026293 | AMEX60DDU001026293 |
| AMEX60DDU001030284 | NAP1L1.S[nr] |
| AMEX60DDU001030222 | AMEX60DDU001030222 |

| | |
|---|---|
| AMEX60DD004902 | RCN1 |
| AMEX60DD029431 | LOC103106808[nr]\|ZNF268[hs] |
| AMEX60DD044948 | ZNF330 |
| AMEX60DDU001010017 | AMEX60DDU001010017 |
| AMEX60DDU001032995 | AMEX60DDU001032995 |
| AMEX60DD019784 | LOC115099912[nr] |
| AMEX60DDU001006193 | AMEX60DDU001006193 |
| AMEX60DDU001034112 | LOC102461666[nr] |
| AMEX60DD030072 | MFAP3 |
| AMEX60DDU001024182 | AMEX60DDU001024182 |
| AMEX60DD016628 | LOC112963351[nr]\|VPS35[hs] |
| AMEX60DDU001011067 | LOC106523072[nr] |
| AMEX60DDU001004930 | AMEX60DDU001004930 |
| AMEX60DD054766 | PIGL |
| AMEX60DD026257 | AB205_0110090[nr]\|ZNF83[hs] |
| AMEX60DDU001022858 | AMEX60DDU001022858 |
| AMEX60DD040907 | AMEX60DD040907 |
| AMEX60DD009991 | LOC101881443[nr]\|DHX8[hs] |
| AMEX60DDU001007486 | LOC102459646[nr] |
| AMEX60DDU001028162 | AMEX60DDU001028162 |
| AMEX60DD042629 | LNPEP |
| AMEX60DD037302 | VMA21 |
| AMEX60DD050201 | AMEX60DD050201 |
| AMEX60DDU001009978 | LOC102932778[nr]\|ZNF551[hs] |
| AMEX60DDU001028791 | AMEX60DDU001028791 |
| AMEX60DDU001022263 | LOC116219103[nr] |
| AMEX60DDU001025291 | AMEX60DDU001025291 |
| AMEX60DD045789 | AMEX60DD045789 |
| AMEX60DD009278 | AMEX60DD009278 |
| AMEX60DDU001032409 | LOC102351810[nr] |
| AMEX60DD031449 | LOC115473577[nr]\|AFMID[hs] |
| AMEX60DD015039 | RPP21 |
| AMEX60DDU001008703 | AMEX60DDU001008703 |
| AMEX60DD009988 | AMEX60DD009988 |
| AMEX60DDU001039868 | LOC113745985[nr] |
| AMEX60DDU001026797 | AMEX60DDU001026797 |
| AMEX60DDU001003454 | AMEX60DDU001003454 |
| AMEX60DDU001041878 | AMEX60DDU001041878 |
| AMEX60DD024179 | SEMA3B[nr]\|SEMA3A[hs] |
| AMEX60DDU001001579 | LOC115079566[nr]\|ACSBG2[hs] |
| AMEX60DDU001040446 | AMEX60DDU001040446 |
| AMEX60DD032563 | GTF3C2 |
| AMEX60DD021678 | UPF2 |
| AMEX60DDU001010172 | AMEX60DDU001010172 |
| AMEX60DD008777 | ZNF76 |

| | |
| --- | --- |
| AMEX60DDU001034085 | AMEX60DDU001034085 |
| AMEX60DD038403 | LOC115085001[nr]\|SERPINB2[hs] |
| AMEX60DDU001041501 | LOC115090287[nr] |
| AMEX60DDU001008884 | AMEX60DDU001008884 |
| AMEX60DD033574 | SDHAF4 |
| AMEX60DD008480 | LOC115469110[nr]\|HARBI1[hs] |
| AMEX60DDU001000174 | LOC115088534[nr]\|HARBI1[hs] |
| AMEX60DDU001013841 | AMEX60DDU001013841 |
| AMEX60DDU001034090 | LOC114595149[nr] |
| AMEX60DD050497 | AMEX60DD050497 |
| AMEX60DD000380 | AMEX60DD000380 |
| AMEX60DDU001033398 | AMEX60DDU001033398 |
| AMEX60DDU001038234 | LOC115088534[nr]\|HARBI1[hs] |
| AMEX60DD046776 | TRAPPC10 |
| AMEX60DDU001011845 | AMEX60DDU001011845 |
| AMEX60DD020005 | LOC106906087[nr]\|KISS1R[hs] |
| AMEX60DD046548 | LOC107106186[nr] |
| AMEX60DD032018 | AMEX60DD032018 |
| AMEX60DD006932 | SLC25A18 |
| AMEX60DD026324 | AMEX60DD026324 |
| AMEX60DDU001022202 | AMEX60DDU001022202 |
| AMEX60DDU001036554 | D4764_14G0000330[nr] |
| AMEX60DD023950 | BRK1 |
| AMEX60DD025476 | SYP |
| AMEX60DDU001022680 | AMEX60DDU001022680 |
| AMEX60DD043208 | NMRK1 |
| AMEX60DD004394 | IRF7 |
| AMEX60DD046727 | LOC111570077[nr] |
| AMEX60DDU001007517 | ZNF507 |
| AMEX60DDU001032965 | AMEX60DDU001032965 |
| AMEX60DD018030 | LOC115640446[nr]\|GBP2[hs] |
| AMEX60DD046443 | ZNF300[nr]\|ZNF268[hs] |
| AMEX60DD054419 | AMEX60DD054419 |
| AMEX60DDU001028339 | AMEX60DDU001028339 |
| AMEX60DD008604 | TMEM9 |
| AMEX60DD054770 | N/A |
| AMEX60DDU001021393 | AMEX60DDU001021393 |
| AMEX60DD009560 | AMEX60DD009560 |
| AMEX60DD031619 | PCP2 |
| AMEX60DD029312 | PVALB.L[nr]\|PVALB[hs] |
| AMEX60DDU001038553 | E1301_TTI023775[nr] |
| AMEX60DD055244 | AMEX60DD055244 |
| AMEX60DDU001039491 | LOC115384260[nr] |
| AMEX60DDU001008120 | LOC111922776[nr] |
| AMEX60DDU001037032 | AMEX60DDU001037032 |

| | |
|---|---|
| AMEX60DD032545 | FNDC4[nr] |
| AMEX60DD049854 | AMEX60DD049854 |
| AMEX60DD004757 | RPL27A |
| AMEX60DDU001024041 | SNAP91[nr] |
| AMEX60DDU001023913 | AMEX60DDU001023913 |
| AMEX60DD006058 | KPNA6.L[nr]\|KPNA6[hs] |
| AMEX60DD023106 | PRDM9 |
| AMEX60DD013209 | ST6GAL1 |
| AMEX60DDU001004949 | AMEX60DDU001004949 |
| AMEX60DDU001026370 | AMEX60DDU001026370 |
| AMEX60DD032399 | LOC115085334[nr] |
| AMEX60DDU001037280 | AMEX60DDU001037280 |
| AMEX60DD009001 | ASZ78_010209[nr]\|MAPKAPK2[hs] |
| AMEX60DD010724 | CLIC1 |
| AMEX60DD025672 | AMEX60DD025672 |
| AMEX60DDU001014940 | AMEX60DDU001014940 |
| AMEX60DD052691 | INPP5A[hs] |
| AMEX60DDU001031392 | AMEX60DDU001031392 |
| AMEX60DD007770 | AMEX60DD007770 |
| AMEX60DDU001003883 | AMEX60DDU001003883 |
| AMEX60DD020580 | MYH11 |
| AMEX60DD021826 | MTPAP |
| AMEX60DD053293 | LOC106705818[nr]\|GTF2IRD2[hs] |
| AMEX60DDU001034182 | AMEX60DDU001034182 |
| AMEX60DDU001040831 | AMEX60DDU001040831 |
| AMEX60DD011980 | PTGR2[nr] |
| AMEX60DD039730 | TMEM68 |
| AMEX60DD012152 | ZNF770 |
| AMEX60DDU001038047 | AMEX60DDU001038047 |
| AMEX60DD012959 | DVL2 |
| AMEX60DDU001021744 | LOC112547415[nr] |
| AMEX60DD004229 | CORO2B |
| AMEX60DD012109 | PLEKHD1 |
| AMEX60DDU001003234 | AMEX60DDU001003234 |
| AMEX60DD004867 | SYT9 |
| AMEX60DDU001018632 | SYT9 |
| AMEX60DDU001039724 | PARPI_0015651[nr] |
| AMEX60DD051071 | LOC109882366[nr]\|ZIC1[hs] |
| AMEX60DDU001026216 | AMEX60DDU001026216 |
| AMEX60DD039468 | USP14 |
| AMEX60DDU001021563 | ZBED6 |
| AMEX60DDU001037257 | AMEX60DDU001037257 |
| AMEX60DD004254 | CIAO2A |
| AMEX60DDU001031674 | AMEX60DDU001031674 |
| AMEX60DDU001009377 | AMEX60DDU001009377 |

| | |
| --- | --- |
| AMEX60DD004043 | USP3 |
| AMEX60DD046617 | GPATCH11 |
| AMEX60DDU001002012 | LOC112543511[nr] |
| AMEX60DDU001032958 | RTL1[hs] |
| AMEX60DD023586 | AMEX60DD023586 |
| AMEX60DDU001005533 | AMEX60DDU001005533 |
| AMEX60DD043724 | AMEX60DD043724 |
| AMEX60DD031414 | LGALS3BP |
| AMEX60DDU001008689 | AMEX60DDU001008689 |
| AMEX60DDU001019696 | AMEX60DDU001019696 |
| AMEX60DD054913 | ROHU_032260[nr]\|HARBI1[hs] |
| AMEX60DD026579 | E1301_TTI005140[nr]\|LOC340211[hs] |
| AMEX60DDU001004988 | RTL1[hs] |
| AMEX60DD051243 | LOC107688180[nr] |
| AMEX60DDU001013049 | LOC114595149[nr] |
| AMEX60DDU001001812 | LOC115588169[nr] |
| AMEX60DDU001007312 | AMEX60DDU001007312 |
| AMEX60DD051111 | LOC112114064[nr]\|FBXO6[hs] |
| AMEX60DDU001029189 | AMEX60DDU001029189 |
| AMEX60DDU001010557 | AMEX60DDU001010557 |
| AMEX60DD008246 | AMEX60DD008246 |
| AMEX60DDU001030775 | AMEX60DDU001030775 |
| AMEX60DDU001021455 | BBIP1[nr] |
| AMEX60DD021374 | AMEX60DD021374 |
| AMEX60DD050669 | AMEX60DD050669 |
| AMEX60DD052685 | CFAP46 |
| AMEX60DD003335 | NGRN |
| AMEX60DDU001014781 | LOC115472519[nr] |
| AMEX60DDU001030937 | AMEX60DDU001030937 |
| AMEX60DDU001012898 | AMEX60DDU001012898 |
| AMEX60DD003496 | AMEX60DD003496 |
| AMEX60DD022978 | AMEX60DD022978 |
| AMEX60DD017968 | AMEX60DD017968 |
| AMEX60DDU001003181 | AMEX60DDU001003181 |
| AMEX60DD001072 | C11H12ORF49[nr]\|C12ORF49[hs] |
| AMEX60DD024651 | SAE1 |
| AMEX60DDU001037509 | AMEX60DDU001037509 |
| AMEX60DD031549 | LOC115094265[nr]\|ZNF25[hs] |
| AMEX60DDU001018297 | AMEX60DDU001018297 |
| AMEX60DD001029 | AMEX60DD001029 |
| AMEX60DD013898 | BABAM1 |
| AMEX60DDU001003216 | N337_11455[nr]\|NADSYN1[hs] |
| AMEX60DD033700 | IBTK |
| AMEX60DD030200 | AMEX60DD030200 |
| AMEX60DDU001013007 | AMEX60DDU001013007 |

| | |
| --- | --- |
| AMEX60DD022571 | AMEX60DD022571 |
| AMEX60DDU001023495 | LOC107575093[nr] |
| AMEX60DD050539 | OJAV_G00135560[nr] |
| AMEX60DD026169 | ATG9B[nr]\|ATG9A[hs] |
| AMEX60DD017093 | ACSF3 |
| AMEX60DD041983 | CUNH5ORF51[nr]\|C5ORF51[hs] |
| AMEX60DDU001024813 | AMEX60DDU001024813 |
| AMEX60DD009757 | AMEX60DD009757 |
| AMEX60DDU001039102 | AMEX60DDU001039102 |
| AMEX60DDU001020776 | AMEX60DDU001020776 |
| AMEX60DDU001017451 | AMEX60DDU001017451 |
| AMEX60DDU001013237 | LOC112844208[nr] |
| AMEX60DDU001011260 | LOC113455277[nr] |
| AMEX60DDU001032489 | ZDHHC8 |
| AMEX60DD021036 | LOC110081184[nr] |
| AMEX60DDU001019891 | AMEX60DDU001019891 |
| AMEX60DD017023 | DR999_PMT13685[nr]\|VPS4A[hs] |
| AMEX60DD025509 | HUWE1 |
| AMEX60DD036194 | NVL |
| AMEX60DDU001001926 | AMEX60DDU001001926 |
| AMEX60DD052802 | LOC115095852[nr]\|HPS1[hs] |
| AMEX60DD019703 | AMEX60DD019703 |
| AMEX60DDU001013090 | AMEX60DDU001013090 |
| AMEX60DDU001017664 | AMEX60DDU001017664 |
| AMEX60DDU001001357 | AMEX60DDU001001357 |
| AMEX60DD049891 | CHRNA10[nr]\|CHRNA9[hs] |
| AMEX60DD008578 | DRAM2 |
| AMEX60DDU001004552 | AMEX60DDU001004552 |
| AMEX60DDU001030644 | AMEX60DDU001030644 |
| AMEX60DD020694 | AMEX60DD020694 |
| AMEX60DD021706 | AMEX60DD021706 |
| AMEX60DD022245 | AMEX60DD022245 |
| AMEX60DD029991 | AMEX60DD029991 |
| AMEX60DD019473 | AMEX60DD019473 |
| AMEX60DD054153 | AMEX60DD054153 |
| AMEX60DDU001008575 | AMEX60DDU001008575 |
| AMEX60DDU001029285 | AMEX60DDU001029285 |
| AMEX60DDU001030416 | LOC100158321[nr] |
| AMEX60DD027097 | LOC104483364[nr]\|PRPF6[hs] |
| AMEX60DD054538 | SMTNL2 |
| AMEX60DD052656 | ZNF518A |
| AMEX60DDU001018472 | AMEX60DDU001018472 |
| AMEX60DD029096 | ATF7IP[nr] |
| AMEX60DD047447 | CHODL |
| AMEX60DD008037 | LOC115099191[nr] |

| | |
|---|---|
| AMEX60DDU001002876 | ZGC:77650[nr]\|ARF5[hs] |
| AMEX60DDU001003759 | AMEX60DDU001003759 |
| AMEX60DD030285 | SLU7 |
| AMEX60DDU001006731 | AMEX60DDU001006731 |
| AMEX60DD011839 | SYT16 |
| AMEX60DD041582 | LOC115464390[nr]\|TRIM38[hs] |
| AMEX60DDU001036761 | H355_002567[nr]\|ADAM23[hs] |
| AMEX60DDU001025087 | AMEX60DDU001025087 |
| AMEX60DD051586 | LOC115456670[nr]\|HES5[hs] |
| AMEX60DD034686 | AMEX60DD034686 |
| AMEX60DDU001018209 | AMEX60DDU001018209 |
| AMEX60DD051672 | DDIT4 |
| AMEX60DD041167 | LOC102944588[nr]\|GIMAP4[hs] |
| AMEX60DD038227 | AMEX60DD038227 |
| AMEX60DDU001004065 | AMEX60DDU001004065 |
| AMEX60DDU001011568 | AMEX60DDU001011568 |
| AMEX60DDU001019035 | AMEX60DDU001019035 |
| AMEX60DD052408 | DEPP1[nr] |
| AMEX60DDU001037521 | AMEX60DDU001037521 |
| AMEX60DD043367 | LURAP1L |
| AMEX60DD014409 | LYSMD1 |
| AMEX60DD048387 | CUNHXORF58[nr]\|CXORF58[hs] |
| AMEX60DD055406 | AMEX60DD055406 |
| AMEX60DDU001017384 | AMEX60DDU001017384 |
| AMEX60DDU001038495 | AMEX60DDU001038495 |
| AMEX60DDU001021216 | AMEX60DDU001021216 |
| AMEX60DD011892 | SLC8A3 |
| AMEX60DD011224 | UBR7 |
| AMEX60DD008686 | CD53 |
| AMEX60DDU001036259 | AMEX60DDU001036259 |
| AMEX60DDU001029192 | AMEX60DDU001029192 |
| AMEX60DDU001005263 | LOC112543511[nr] |
| AMEX60DD054403 | MMP28 |
| AMEX60DD045302 | CEP44 |
| AMEX60DD006640 | LOC101942723[nr] |
| AMEX60DD025397 | B3GAT3 |
| AMEX60DD031512 | MONAX_5E018747[nr]\|DUS1L[hs] |
| AMEX60DDU001039149 | LOC115422500[nr]\|HARBI1[hs] |
| AMEX60DDU001016120 | AMEX60DDU001016120 |
| AMEX60DD041517 | FANCG |
| AMEX60DD042791 | AMEX60DD042791 |
| AMEX60DD013240 | AMEX60DD013240 |
| AMEX60DD047625 | GPR34[nr] |
| AMEX60DD056147 | CNTNAP5 |
| AMEX60DDU001005522 | AMEX60DDU001005522 |

| | |
| --- | --- |
| AMEX60DDU001026393 | AMEX60DDU001026393 |
| AMEX60DDU001018073 | LOC112547415[nr] |
| AMEX60DD040259 | RIMS2[hs] |
| AMEX60DDU001032539 | LOC108800739[nr] |
| AMEX60DDU001030776 | AMEX60DDU001030776 |
| AMEX60DD036594 | AMEX60DD036594 |
| AMEX60DD051650 | LRRC20 |
| AMEX60DD051239 | B3GALT6 |
| AMEX60DDU001000879 | LOC106702273[nr]\|ENV[hs] |
| AMEX60DD018382 | SLC44A3 |
| AMEX60DD054103 | AMEX60DD054103 |
| AMEX60DD034260 | ENPP1 |
| AMEX60DD028138 | AMEX60DD028138 |
| AMEX60DDU001030729 | AMEX60DDU001030729 |
| AMEX60DD020413 | MAPK8IP3 |
| AMEX60DDU001027910 | AMEX60DDU001027910 |
| AMEX60DDU001027703 | AMEX60DDU001027703 |
| AMEX60DD041397 | MCUR1 |
| AMEX60DD052571 | PANK1 |
| AMEX60DDU001036888 | AMEX60DDU001036888 |
| AMEX60DD028880 | AMEX60DD028880 |
| AMEX60DD049921 | LOC102940994[nr]\|TRIM27[hs] |
| AMEX60DD002400 | STAG1 |
| AMEX60DD056438 | LOC114907357[nr]\|ZNF268[hs] |
| AMEX60DDU001021612 | AMEX60DDU001021612 |
| AMEX60DD041921 | LOC115462943[nr]\|CPLANE1[hs] |
| AMEX60DD020930 | COG7 |
| AMEX60DDU001013754 | AMEX60DDU001013754 |
| AMEX60DD010375 | MGAT1 |
| AMEX60DD004627 | LOC115079057[nr]\|PPP1R12B[hs] |
| AMEX60DD048540 | AMEX60DD048540 |
| AMEX60DD012742 | NLGN2 |
| AMEX60DD049014 | FNDC3A |
| AMEX60DDU001025875 | LOC114651211[nr] |
| AMEX60DDU001020090 | LOC112545447[nr] |
| AMEX60DD051980 | AMEX60DD051980 |
| AMEX60DD003012 | AMEX60DD003012 |
| AMEX60DD011716 | LOC116153375[nr] |
| AMEX60DD000928 | Z043_110971[nr]\|P2RX2[hs] |
| AMEX60DD010878 | AMEX60DD010878 |
| AMEX60DDU001021817 | PARPI_0017113[nr] |
| AMEX60DDU001019793 | AMEX60DDU001019793 |
| AMEX60DD007254 | AMEX60DD007254 |
| AMEX60DDU001006667 | LOC112547415[nr] |
| AMEX60DD036113 | GPATCH2 |

| | |
| --- | --- |
| AMEX60DDU001021459 | DPX16_12726[nr] |
| AMEX60DDU001036939 | LOC102461666[nr] |
| AMEX60DDU001009715 | AMEX60DDU001009715 |
| AMEX60DD017051 | SPIRE2 |
| AMEX60DD035610 | RAB1A[nr] |
| AMEX60DD015471 | ADGRG1 |
| AMEX60DD041281 | LOC112104224[nr]\|ZNF180[hs] |
| AMEX60DDU001007805 | AMEX60DDU001007805 |
| AMEX60DD017118 | APRT |
| AMEX60DDU001034847 | AMEX60DDU001034847 |
| AMEX60DD032183 | LOC115078055[nr]\|TRIM38[hs] |
| AMEX60DD046134 | THNSL2 |
| AMEX60DDU001022488 | AMEX60DDU001022488 |
| AMEX60DD042873 | CSNK1G3.L[nr]\|CSNK1G3[hs] |
| AMEX60DD045554 | LNX1 |
| AMEX60DDU001001690 | AMEX60DDU001001690 |
| AMEX60DD008587 | CELSR2 |
| AMEX60DD028650 | L3MBTL1 |
| AMEX60DDU001001099 | AMEX60DDU001001099 |
| AMEX60DDU001007284 | LOC111947684[nr] |
| AMEX60DD010968 | CD1C[hs] |
| AMEX60DDU001032447 | AMEX60DDU001032447 |
| AMEX60DD011157 | HEATR5B |
| AMEX60DDU001033302 | AMEX60DDU001033302 |
| AMEX60DD039335 | CCDC102B |
| AMEX60DDU001001709 | AMEX60DDU001001709 |
| AMEX60DDU001039191 | AMEX60DDU001039191 |
| AMEX60DDU001003459 | LOC101939844[nr]\|GNS[hs] |
| AMEX60DD001317 | E2I00_017014[nr]\|OGDH[hs] |
| AMEX60DD043037 | UNKNOWN[hs] |
| AMEX60DD014585 | SPPL2B |
| AMEX60DD005523 | LOC115460730[nr] |
| AMEX60DD019850 | LOC115100039[nr]\|DMAP1[hs] |
| AMEX60DD004600 | AMEX60DD004600 |
| AMEX60DDU001030841 | PARPI_0026573[nr] |
| AMEX60DDU001037867 | AMEX60DDU001037867 |
| AMEX60DD005861 | CDCA8 |
| AMEX60DD000453 | RAB36 |
| AMEX60DD042566 | AMEX60DD042566 |
| AMEX60DDU001014444 | AMEX60DDU001014444 |
| AMEX60DDU001035939 | AMEX60DDU001035939 |
| AMEX60DD014626 | LOC115078259[nr]\|APCS[hs] |
| AMEX60DD053263 | GRK5 |
| AMEX60DD020922 | LOC102461666[nr] |
| AMEX60DDU001016065 | AMEX60DDU001016065 |

| | |
|---|---|
| AMEX60DDU001016595 | LOC115090287[nr] |
| AMEX60DD020281 | LLAP_13103[nr]\|ECI1[hs] |
| AMEX60DD048888 | AMEX60DD048888 |
| AMEX60DDU001011431 | AMEX60DDU001011431 |
| AMEX60DDU001014700 | AMEX60DDU001014700 |
| AMEX60DDU001031497 | AMEX60DDU001031497 |
| AMEX60DDU001029619 | LOC106702273[nr] |
| AMEX60DD019264 | NEGR1[hs] |
| AMEX60DD001746 | MYNN |
| AMEX60DD046864 | MAN1A2 |
| AMEX60DDU001021387 | LOC108710362[nr] |
| AMEX60DD029243 | RPL3.L[nr]\|RPL3[hs] |
| AMEX60DD050423 | SETX |
| AMEX60DD024573 | SIPA1L3 |
| AMEX60DDU001024336 | AMEX60DDU001024336 |
| AMEX60DDU001037330 | LOC102444972[nr] |
| AMEX60DD056481 | LOC108803380[nr]\|ZNF268[hs] |
| AMEX60DD004160 | POLG |
| AMEX60DDU001016234 | AMEX60DDU001016234 |
| AMEX60DD031673 | TRAPPC5 |
| AMEX60DDU001022615 | AMEX60DDU001022615 |
| AMEX60DDU001013118 | AMEX60DDU001013118 |
| AMEX60DD002873 | ANK1 |
| AMEX60DD029915 | LOC108309766[nr]\|SMARCC2[hs] |
| AMEX60DD005558 | AMEX60DD005558 |
| AMEX60DDU001014177 | AMEX60DDU001014177 |
| AMEX60DDU001017949 | AMEX60DDU001017949 |
| AMEX60DDU001033280 | SBK1 |
| AMEX60DD056431 | LOC106499095[nr]\|MYO10[hs] |
| AMEX60DDU001010570 | LOC106098505[nr] |
| AMEX60DD001099 | E1301_TTI023775[nr] |
| AMEX60DDU001005365 | AMEX60DDU001005365 |
| AMEX60DD036545 | LOC113433351[nr]\|PACS1[hs] |
| AMEX60DD010081 | P3H4 |
| AMEX60DDU001007108 | AMEX60DDU001007108 |
| AMEX60DD005722 | AB205_0077900[nr] |
| AMEX60DDU001004040 | AMEX60DDU001004040 |
| AMEX60DDU001014786 | LOC115075651[nr] |
| AMEX60DD014406 | CFAP20 |
| AMEX60DDU001040379 | AMEX60DDU001040379 |
| AMEX60DDU001030082 | AMEX60DDU001030082 |
| AMEX60DDU001005034 | GGA3 |
| AMEX60DD001175 | COPE |
| AMEX60DDU001022535 | AMEX60DDU001022535 |
| AMEX60DD014854 | TRIM46 |

| | |
| --- | --- |
| AMEX60DDU001029832 | AMEX60DDU001029832 |
| AMEX60DDU001041617 | AMEX60DDU001041617 |
| AMEX60DDU001037744 | AMEX60DDU001037744 |
| AMEX60DD046571 | LOC107537844[nr]|ZNF300[hs] |
| AMEX60DD030417 | ROHU_010238[nr] |
| AMEX60DDU001025800 | AMEX60DDU001025800 |
| AMEX60DDU001005555 | AMEX60DDU001005555 |
| AMEX60DD014617 | LOC115078259[nr]|CRP[hs] |
| AMEX60DD033078 | LDAH |
| AMEX60DDU001041638 | AMEX60DDU001041638 |
| AMEX60DDU001013930 | LOC109045530[nr] |
| AMEX60DDU001028980 | AMEX60DDU001028980 |
| AMEX60DD005318 | SLC39A13 |
| AMEX60DD042469 | CCDC125 |
| AMEX60DD007860 | TSNARE1 |
| AMEX60DDU001030875 | AMEX60DDU001030875 |
| AMEX60DD044860 | SPATA5 |
| AMEX60DD028625 | DHX35 |
| AMEX60DD005462 | AMEX60DD005462 |
| AMEX60DD033717 | AMEX60DD033717 |
| AMEX60DDU001032597 | LOC114595149[nr] |
| AMEX60DD036911 | LOC115163785[nr]|CLIC6[hs] |
| AMEX60DDU001004588 | AMEX60DDU001004588 |
| AMEX60DDU001009683 | AMEX60DDU001009683 |
| AMEX60DDU001028066 | LOC112543511[nr] |
| AMEX60DDU001036225 | LOC108701822[nr] |
| AMEX60DDU001010252 | AMEX60DDU001010252 |
| AMEX60DDU001028359 | AMEX60DDU001028359 |
| AMEX60DD025392 | AMEX60DD025392 |
| AMEX60DDU001022734 | AMEX60DDU001022734 |
| AMEX60DDU001033192 | LOC108791230[nr] |
| AMEX60DD032500 | AMEX60DD032500 |
| AMEX60DDU001020161 | AMEX60DDU001020161 |
| AMEX60DD022986 | ZNF629 |
| AMEX60DD051682 | LOC100936752[nr] |
| AMEX60DDU001037077 | AMEX60DDU001037077 |
| AMEX60DD052258 | AMEX60DD052258 |
| AMEX60DD052414 | ERCC6[nr] |
| AMEX60DDU001023210 | AMEX60DDU001023210 |
| AMEX60DDU001027649 | AMEX60DDU001027649 |
| AMEX60DD036197 | EOD39_18453[nr]|WDR26[hs] |
| AMEX60DD030879 | AMEX60DD030879 |
| AMEX60DDU001027471 | LOC103281815[nr]|LOC105373926[hs] |
| AMEX60DDU001008168 | AMEX60DDU001008168 |
| AMEX60DDU001016438 | DPX16_3403[nr] |

| | |
|---|---|
| AMEX60DDU001027311 | XELAEV_18025005MG[nr] |
| AMEX60DD031557 | LOC115094715[nr]\|ZNF551[hs] |
| AMEX60DD031089 | AMEX60DD031089 |
| AMEX60DD053627 | DR999_PMT10936[nr]\|DCPS[hs] |
| AMEX60DD045408 | CLG4H4ORF47[nr]\|C4ORF47[hs] |
| AMEX60DD049790 | AMEX60DD049790 |
| AMEX60DDU001039468 | E1301_TTI003913[nr] |
| AMEX60DDU001001349 | LOC115082057[nr]\|MOGAT2[hs] |
| AMEX60DDU001002288 | AMEX60DDU001002288 |
| AMEX60DD005377 | RPA2 |
| AMEX60DDU001005056 | AMEX60DDU001005056 |
| AMEX60DD040539 | AMEX60DD040539 |
| AMEX60DD054820 | AB205_0104440[nr]\|CRYBB1[hs] |
| AMEX60DD018889 | GPSM2 |
| AMEX60DD001389 | SNRPG |
| AMEX60DDU001018498 | AMEX60DDU001018498 |
| AMEX60DD050307 | SPOUT1[nr] |
| AMEX60DD031898 | AMEX60DD031898 |
| AMEX60DDU001037154 | LOC103306367[nr] |
| AMEX60DDU001004962 | AMEX60DDU001004962 |
| AMEX60DD004363 | AMEX60DD004363 |
| AMEX60DDU001011389 | CADR_000023205[nr]\|FBXO28[hs] |
| AMEX60DD012251 | AMEX60DD012251 |
| AMEX60DD040355 | AMEX60DD040355 |
| AMEX60DDU001005360 | N/A |
| AMEX60DDU001024265 | AMEX60DDU001024265 |
| AMEX60DDU001014055 | AMEX60DDU001014055 |
| AMEX60DDU001016219 | LOC109099806[nr]\|HARBI1[hs] |
| AMEX60DDU001036326 | LOC112545447[nr] |
| AMEX60DD030145 | CSF1R |
| AMEX60DDU001014928 | LOC104517317[nr]\|TMEM267[hs] |
| AMEX60DD044625 | LOC114595149[nr] |
| AMEX60DDU001000838 | AMEX60DDU001000838 |
| AMEX60DD012905 | TRIP6 |
| AMEX60DD056483 | LOC108803380[nr]\|LOC90346[hs] |
| AMEX60DD001001 | RHBDD3 |
| AMEX60DD013780 | LOC115638838[nr]\|TLE2[hs] |
| AMEX60DD046336 | LOC102477585[nr]\|NME2[hs] |
| AMEX60DDU001023524 | LOC102444972[nr] |
| AMEX60DDU001041074 | LOC106702273[nr]\|ENV[hs] |
| AMEX60DD013827 | LOC115097706[nr]\|SMN2[hs] |
| AMEX60DDU001019754 | AMEX60DDU001019754 |
| AMEX60DDU001036418 | AMEX60DDU001036418 |
| AMEX60DD024484 | AXL |
| AMEX60DD016596 | LONP2 |

| | |
|---|---|
| AMEX60DD026710 | DUI87_20158[nr]\|YBX3[hs] |
| AMEX60DDU001008420 | AMEX60DDU001008420 |
| AMEX60DD054506 | AMEX60DD054506 |
| AMEX60DD019079 | KYAT3 |
| AMEX60DDU001030747 | DPX16_21124[nr] |
| AMEX60DD003302 | LOC114789635[nr] |
| AMEX60DD018532 | AMEX60DD018532 |
| AMEX60DDU001015282 | AMEX60DDU001015282 |
| AMEX60DD004216 | TIPIN |
| AMEX60DD000264 | GSC2 |
| AMEX60DD032606 | AMEX60DD032606 |
| AMEX60DDU001000372 | AMEX60DDU001000372 |
| AMEX60DDU001035200 | AMEX60DDU001035200 |
| AMEX60DDU001012158 | AMEX60DDU001012158 |
| AMEX60DD048241 | MAP7D2 |
| AMEX60DD056261 | LOC115474387[nr]\|PNKD[hs] |
| AMEX60DD015965 | AMEX60DD015965 |
| AMEX60DD030176 | AMEX60DD030176 |
| AMEX60DD017595 | LOC107552765[nr]\|CHMP2A[hs] |
| AMEX60DDU001003303 | AMEX60DDU001003303 |
| AMEX60DD043249 | UBQLN1 |
| AMEX60DD008039 | AMEX60DD008039 |
| AMEX60DD038028 | LOC103565813[nr]\|BBS9[hs] |
| AMEX60DD002403 | MSL2 |
| AMEX60DDU001017991 | AMEX60DDU001017991 |
| AMEX60DDU001035846 | AMEX60DDU001035846 |
| AMEX60DD035542 | RPS13 |
| AMEX60DD051323 | PRKCZ |
| AMEX60DD038788 | DAP |
| AMEX60DDU001011306 | AMEX60DDU001011306 |
| AMEX60DD003914 | UBL7 |
| AMEX60DD012411 | LOC114789635[nr]\|ZNF420[hs] |
| AMEX60DD031785 | CHCHD5 |
| AMEX60DD023986 | AMEX60DD023986 |
| AMEX60DD010515 | LOC115081430[nr]\|ATP6V1G2[hs] |
| AMEX60DD001047 | AMEX60DD001047 |
| AMEX60DD023358 | AMEX60DD023358 |
| AMEX60DD042542 | AMEX60DD042542 |
| AMEX60DD028779 | AMEX60DD028779 |
| AMEX60DDU001014268 | AMEX60DDU001014268 |
| AMEX60DD039469 | ROCK1 |
| AMEX60DDU001015603 | AMEX60DDU001015603 |
| AMEX60DD034361 | AMEX60DD034361 |
| AMEX60DDU001005170 | AMEX60DDU001005170 |
| AMEX60DDU001008570 | LOC102461666[nr] |

| | |
| --- | --- |
| AMEX60DDU001016771 | AMEX60DDU001016771 |
| AMEX60DD024826 | LOC115480781[nr]\|RSPH4A[hs] |
| AMEX60DDU001003597 | AMEX60DDU001003597 |
| AMEX60DDU001021372 | LOC112545658[nr] |
| AMEX60DDU001040282 | AMEX60DDU001040282 |
| AMEX60DDU001029096 | AMEX60DDU001029096 |
| AMEX60DD050138 | LCMT2 |
| AMEX60DD034769 | POLR3F |
| AMEX60DDU001028987 | AMEX60DDU001028987 |
| AMEX60DD026125 | AURKB |
| AMEX60DD015524 | CMTR2 |
| AMEX60DDU001019675 | AMEX60DDU001019675 |
| AMEX60DD002602 | AMEX60DD002602 |
| AMEX60DD030459 | NDUFA6[hs] |
| AMEX60DD055661 | DCAF17 |
| AMEX60DD048186 | AMEX60DD048186 |
| AMEX60DD044181 | AMEX60DD044181 |
| AMEX60DD038095 | MPLKIP |
| AMEX60DD051592 | HES5.7[nr]\|HES5[hs] |
| AMEX60DD017677 | CYLD |
| AMEX60DD018860 | AMEX60DD018860 |
| AMEX60DDU001002502 | AMEX60DDU001002502 |
| AMEX60DD039978 | ZBTB10 |
| AMEX60DDU001035703 | AMEX60DDU001035703 |
| AMEX60DD000051 | DHX37[hs] |
| AMEX60DD016844 | LOC111947684[nr] |
| AMEX60DD022224 | GATAD1 |
| AMEX60DDU001024954 | AMEX60DDU001024954 |
| AMEX60DDU001022333 | AMEX60DDU001022333 |
| AMEX60DD041819 | NEDD4L[nr] |
| AMEX60DDU001029812 | LOC106705729[nr] |
| AMEX60DDU001037527 | LOC102461666[nr] |
| AMEX60DDU001022054 | AMEX60DDU001022054 |
| AMEX60DDU001033645 | AMEX60DDU001033645 |
| AMEX60DD024328 | AMEX60DD024328 |
| AMEX60DD045652 | PDS5A |
| AMEX60DD033399 | AMEX60DD033399 |
| AMEX60DDU001010253 | LOC102461666[nr] |
| AMEX60DDU001017409 | AMEX60DDU001017409 |
| AMEX60DD041427 | LOC114595135[nr]\|ZNF850[hs] |
| AMEX60DDU001003996 | AMEX60DDU001003996 |
| AMEX60DDU001017777 | AMEX60DDU001017777 |
| AMEX60DD014434 | SCAMP4 |
| AMEX60DD047270 | ATP5PO |
| AMEX60DDU001036427 | AMEX60DDU001036427 |

| | |
| --- | --- |
| AMEX60DD044772 | JADE1 |
| AMEX60DDU001006479 | IP6K3[nr] |
| AMEX60DDU001035075 | AMEX60DDU001035075 |
| AMEX60DD021435 | EOD39_4332[nr]\|LOC400499[hs] |
| AMEX60DDU001026470 | AMEX60DDU001026470 |
| AMEX60DDU001028024 | AMEX60DDU001028024 |
| AMEX60DDU001013385 | LOC111606787[nr]\|ENV[hs] |
| AMEX60DD050912 | COQ4 |
| AMEX60DDU001035641 | LOC115094109[nr] |
| AMEX60DDU001030607 | LOC104495438[nr]\|ATRNL1[hs] |
| AMEX60DDU001010878 | AMEX60DDU001010878 |
| AMEX60DD009164 | AMEX60DD009164 |
| AMEX60DDU001005317 | LOC112543511[nr] |
| AMEX60DD039931 | CRISPLD1 |
| AMEX60DD039450 | ADCYAP1 |
| AMEX60DD029868 | SPRY4[nr]\|SPRYD4[hs] |
| AMEX60DD049992 | CENPJ |
| AMEX60DDU001028484 | LOC115478127[nr] |
| AMEX60DD007200 | AMEX60DD007200 |
| AMEX60DD003594 | HDC[hs] |
| AMEX60DDU001014934 | AMEX60DDU001014934 |
| AMEX60DD035630 | PELI1 |
| AMEX60DDU001032805 | AMEX60DDU001032805 |
| AMEX60DDU001031968 | AMEX60DDU001031968 |
| AMEX60DD013934 | SUGP1.L[nr]\|SUGP1[hs] |
| AMEX60DD015533 | MTSS2 |
| AMEX60DDU001030051 | E1301_TTI023775[nr]\|LOC100130764[hs] |
| AMEX60DDU001021843 | CDK5RAP3 |
| AMEX60DD016709 | DR999_PMT01683[nr]\|TSHZ3[hs] |
| AMEX60DD000103 | SFSWAP |
| AMEX60DDU001006951 | AMEX60DDU001006951 |
| AMEX60DD035705 | AMEX60DD035705 |
| AMEX60DDU001021402 | AMEX60DDU001021402 |
| AMEX60DDU001025971 | AMEX60DDU001025971 |
| AMEX60DDU001026764 | AMEX60DDU001026764 |
| AMEX60DDU001016565 | LOC112141283[nr] |
| AMEX60DDU001012786 | AMEX60DDU001012786 |
| AMEX60DDU001027174 | AMEX60DDU001027174 |
| AMEX60DDU001038141 | AMEX60DDU001038141 |
| AMEX60DDU001007195 | AMEX60DDU001007195 |
| AMEX60DD043232 | LOC115084588[nr] |
| AMEX60DD023810 | C4H3ORF14[nr]\|C3ORF14[hs] |
| AMEX60DD034522 | C3H1ORF131[nr]\|C1ORF131[hs] |
| AMEX60DDU001036632 | LOC110073471[nr] |
| AMEX60DD046954 | CFAP91[hs] |

| | |
| --- | --- |
| AMEX60DDU001023907 | ROHU_007131[nr] |
| AMEX60DDU001001287 | AMEX60DDU001001287 |
| AMEX60DDU001002489 | ROHU_019343[nr]\|ENV[hs] |
| AMEX60DDU001033353 | AMEX60DDU001033353 |
| AMEX60DDU001039586 | AMEX60DDU001039586 |
| AMEX60DDU001020734 | AMEX60DDU001020734 |
| AMEX60DD040626 | AMEX60DD040626 |
| AMEX60DD011217 | UNC79 |
| AMEX60DD011405 | AK7.S[nr]\|AK7[hs] |
| AMEX60DD034452 | MRPS5 |
| AMEX60DDU001030161 | LOC115083223[nr]\|HARBI1[hs] |
| AMEX60DDU001029476 | AMEX60DDU001029476 |
| AMEX60DDU001017010 | AMEX60DDU001017010 |
| AMEX60DDU001008724 | LOC102461666[nr] |
| AMEX60DDU001036824 | LOC115090287[nr] |
| AMEX60DDU001012304 | LOC114455105[nr] |
| AMEX60DD018221 | AMEX60DD018221 |
| AMEX60DDU001029224 | AMEX60DDU001029224 |
| AMEX60DD006980 | LOC102453191[nr]\|PARP12[hs] |
| AMEX60DD050323 | MIGA2 |
| AMEX60DDU001013728 | AMEX60DDU001013728 |
| AMEX60DDU001033837 | WDR81 |
| AMEX60DD037745 | AMEX60DD037745 |
| AMEX60DD014518 | LOC115480951[nr]\|MYO1F[hs] |
| AMEX60DDU001020306 | AMEX60DDU001020306 |
| AMEX60DD004379 | AMEX60DD004379 |
| AMEX60DDU001034844 | ATPAF1 |
| AMEX60DDU001021785 | AMEX60DDU001021785 |
| AMEX60DDU001036126 | AMEX60DDU001036126 |
| AMEX60DD001025 | LOC113837993[nr] |
| AMEX60DDU001038997 | UY3_19062[nr] |
| AMEX60DD007067 | AMEX60DD007067 |
| AMEX60DDU001011470 | AMEX60DDU001011470 |
| AMEX60DDU001025538 | AMEX60DDU001025538 |
| AMEX60DD024903 | LOC114595149[nr] |
| AMEX60DD032575 | ATRAID |
| AMEX60DD041419 | DR999_PMT21447[nr]\|RGP1[hs] |
| AMEX60DD050342 | PRRX2 |
| AMEX60DDU001025744 | AMEX60DDU001025744 |
| AMEX60DDU001011837 | LOC102934264[nr] |
| AMEX60DDU001029257 | GSONMT00055939001[nr] |
| AMEX60DDU001041782 | LOC115077192[nr] |
| AMEX60DDU001004672 | AMEX60DDU001004672 |
| AMEX60DDU001033161 | AMEX60DDU001033161 |
| AMEX60DD046653 | LOXL3[nr] |

| | |
| --- | --- |
| AMEX60DDU001003326 | VMD2[nr] |
| AMEX60DD029077 | LOC115084939[nr]\|SOCS1[hs] |
| AMEX60DD046053 | FAM53A |
| AMEX60DD034721 | TRMT11 |
| AMEX60DD024001 | AMEX60DD024001 |
| AMEX60DDU001034405 | AMEX60DDU001034405 |
| AMEX60DD027224 | MAPRE1.L[nr]\|MAPRE1[hs] |
| AMEX60DD001181 | LOC115100799[nr]\|DGCR6[hs] |
| AMEX60DDU001016235 | AMEX60DDU001016235 |
| AMEX60DDU001036607 | AMEX60DDU001036607 |
| AMEX60DDU001003217 | AMEX60DDU001003217 |
| AMEX60DD055485 | TRPM8 |
| AMEX60DD017500 | LOC103803834[nr]\|PLCG2[hs] |
| AMEX60DDU001036576 | LOC115088534[nr] |
| AMEX60DDU001011058 | AMEX60DDU001011058 |
| AMEX60DD008284 | AMEX60DD008284 |
| AMEX60DDU001032926 | E1301_TTI003913[nr] |
| AMEX60DDU001039079 | AMEX60DDU001039079 |
| AMEX60DD051408 | RABGAP1L |
| AMEX60DD013311 | AMEX60DD013311 |
| AMEX60DD033540 | AMEX60DD033540 |
| AMEX60DD035987 | AMEX60DD035987 |
| AMEX60DD048743 | AMEX60DD048743 |
| AMEX60DDU001033387 | AMEX60DDU001033387 |
| AMEX60DDU001023206 | AMEX60DDU001023206 |
| AMEX60DD050683 | AMEX60DD050683 |
| AMEX60DD013248 | LOC102461666[nr] |
| AMEX60DDU001040995 | LOC108717559[nr] |
| AMEX60DD003063 | DIS3L2 |
| AMEX60DD019516 | USP24 |
| AMEX60DD031734 | AMEX60DD031734 |
| AMEX60DDU001037882 | AMEX60DDU001037882 |
| AMEX60DD040965 | LOC111747560[nr]\|PRDM9[hs] |
| AMEX60DD025128 | LOC115098114[nr]\|SSTR1[hs] |
| AMEX60DDU001016758 | AMEX60DDU001016758 |
| AMEX60DDU001038566 | NAP1L1.S[nr] |
| AMEX60DDU001007727 | AMEX60DDU001007727 |
| AMEX60DDU001000053 | AMEX60DDU001000053 |
| AMEX60DD026762 | LOC101944505[nr] |
| AMEX60DDU001039187 | AMEX60DDU001039187 |
| AMEX60DDU001005873 | GSONMT00055939001[nr] |
| AMEX60DDU001028310 | AMEX60DDU001028310 |
| AMEX60DDU001037455 | AMEX60DDU001037455 |
| AMEX60DDU001006550 | LOC109070583[nr] |
| AMEX60DDU001020801 | LOC115396492[nr] |

| | |
|---|---|
| AMEX60DD049944 | AMEX60DD049944 |
| AMEX60DD002399 | STAG1.S[nr]\|STAG1[hs] |
| AMEX60DD047639 | LOC112116994[nr]\|CXORF38[hs] |
| AMEX60DDU001016094 | AMEX60DDU001016094 |
| AMEX60DD041380 | TPM2[nr]\|TPM4[hs] |
| AMEX60DDU001015797 | LOC112843956[nr] |
| AMEX60DDU001003829 | AMEX60DDU001003829 |
| AMEX60DD009445 | METTL3[nr] |
| AMEX60DD033634 | SENP6 |
| AMEX60DD021615 | CNPY1 |
| AMEX60DDU001031571 | AMEX60DDU001031571 |
| AMEX60DDU001012214 | AMEX60DDU001012214 |
| AMEX60DDU001009953 | AMEX60DDU001009953 |
| AMEX60DD000144 | AMEX60DD000144 |
| AMEX60DDU001021678 | AMEX60DDU001021678 |
| AMEX60DDU001001390 | XELAEV_18018506MG[nr] |
| AMEX60DD005927 | TEKT2 |
| AMEX60DDU001021872 | XELAEV_18023478MG[nr] |
| AMEX60DD049823 | KCNE3[hs] |
| AMEX60DDU001034536 | AMEX60DDU001034536 |
| AMEX60DD017358 | AMEX60DD017358 |
| AMEX60DD019709 | CMPK1 |
| AMEX60DD005504 | TRNAU1AP |
| AMEX60DD047871 | DR999_PMT09680[nr]\|ARSD[hs] |
| AMEX60DD054102 | DYNLL1[nr]\|DYNLL2[hs] |
| AMEX60DDU001023140 | AMEX60DDU001023140 |
| AMEX60DD011442 | MRPL17 |
| AMEX60DD055288 | AMEX60DD055288 |
| AMEX60DDU001028069 | AMEX60DDU001028069 |
| AMEX60DDU001006481 | HNRNPA1[nr] |
| AMEX60DDU001015013 | LOC106732724[nr] |
| AMEX60DD000718 | CMKLR1 |
| AMEX60DD027576 | AMEX60DD027576 |
| AMEX60DD045310 | GPM6A |
| AMEX60DDU001003998 | AMEX60DDU001003998 |
| AMEX60DDU001006782 | AMEX60DDU001006782 |
| AMEX60DD047234 | SETD4 |
| AMEX60DD038396 | WRNIP1[nr] |
| AMEX60DD022929 | LOC114005830[nr]\|ZNF182[hs] |
| AMEX60DD051708 | ZFAND4[nr] |
| AMEX60DD034155 | DR999_PMT02115[nr]\|CEP85L[hs] |
| AMEX60DDU001003905 | AMEX60DDU001003905 |
| AMEX60DD050987 | PRPF4 |
| AMEX60DDU001021105 | AMEX60DDU001021105 |
| AMEX60DD041525 | AMEX60DD041525 |

| | |
|---|---|
| AMEX60DD018075 | AMEX60DD018075 |
| AMEX60DDU001041654 | AMEX60DDU001041654 |
| AMEX60DD056640 | LOC114789697[nr]\|ZNF551[hs] |
| AMEX60DD052087 | AMEX60DD052087 |
| AMEX60DD036522 | LOC101933521[nr] |
| AMEX60DDU001008659 | AMEX60DDU001008659 |
| AMEX60DD043366 | LURAP1L |
| AMEX60DDU001006992 | LOC112543511[nr] |
| AMEX60DDU001033887 | AMEX60DDU001033887 |
| AMEX60DDU001033874 | AMEX60DDU001033874 |
| AMEX60DDU001011952 | AMEX60DDU001011952 |
| AMEX60DD054957 | AMEX60DD054957 |
| AMEX60DD014460 | AP3D1 |
| AMEX60DDU001023327 | TMEM39B |
| AMEX60DDU001006635 | E1301_TTI013651[nr] |
| AMEX60DDU001020825 | AMEX60DDU001020825 |
| AMEX60DD021424 | TXNDC11 |
| AMEX60DDU001002448 | LOC113657777[nr] |
| AMEX60DD020871 | AMEX60DD020871 |
| AMEX60DD001024 | LOC100336617[nr] |
| AMEX60DD023273 | LOC100336617[nr] |
| AMEX60DD018940 | LOC115081673[nr]\|IFI44L[hs] |
| AMEX60DD002252 | RNF168 |
| AMEX60DDU001022250 | AMEX60DDU001022250 |
| AMEX60DD004150 | PEX11A |
| AMEX60DD038360 | AMEX60DD038360 |
| AMEX60DD027942 | REEP2 |
| AMEX60DD026766 | AMEX60DD026766 |
| AMEX60DD049862 | CLPB |
| AMEX60DD013474 | EEF1A1[hs] |
| AMEX60DD004294 | CFAP161 |
| AMEX60DD000526 | RPLP0.L[nr]\|RPLP0[hs] |
| AMEX60DDU001024585 | LOC106531661[nr] |
| AMEX60DD056451 | LOC108803380[nr]\|ZNF84[hs] |
| AMEX60DDU001010251 | LOC115400030[nr] |
| AMEX60DD011513 | DR999_PMT01427[nr]\|CHST14[hs] |
| AMEX60DDU001012239 | AMEX60DDU001012239 |
| AMEX60DDU001003375 | VAMP8 |
| AMEX60DD002006 | LOC568735[nr] |
| AMEX60DDU001027613 | AMEX60DDU001027613 |
| AMEX60DDU001011196 | AMEX60DDU001011196 |
| AMEX60DDU001024931 | AMEX60DDU001024931 |
| AMEX60DD008213 | GRIP1 |
| AMEX60DD049225 | AMEX60DD049225 |
| AMEX60DD001924 | SELENOT |

| | |
|---|---|
| AMEX60DD018018 | RPS19[nr] |
| AMEX60DDU001038214 | AMEX60DDU001038214 |
| AMEX60DD026994 | KCNQ2 |
| AMEX60DD025856 | LOC115475553[nr]\|FAM220A[hs] |
| AMEX60DD033736 | LOC115464823[nr]\|SNAP91[hs] |
| AMEX60DDU001040832 | AMEX60DDU001040832 |
| AMEX60DDU001040562 | PARPI_0029261[nr] |
| AMEX60DDU001007943 | AMEX60DDU001007943 |
| AMEX60DD036677 | AMEX60DD036677 |
| AMEX60DD043184 | LOC115821825[nr] |
| AMEX60DD029637 | AMEX60DD029637 |
| AMEX60DD008911 | AMEX60DD008911 |
| AMEX60DDU001036836 | GSONMT00055939001[nr] |
| AMEX60DDU001041632 | AMEX60DDU001041632 |
| AMEX60DD030991 | MBTD1 |
| AMEX60DD004969 | LOC115124397[nr]\|PRPS1[hs] |
| AMEX60DDU001009573 | LOC115396492[nr] |
| AMEX60DDU001007340 | LOC107982642[nr] |
| AMEX60DD015415 | CPNE2 |
| AMEX60DDU001012843 | AMEX60DDU001012843 |
| AMEX60DDU001032807 | AMEX60DDU001032807 |
| AMEX60DDU001033760 | AMEX60DDU001033760 |
| AMEX60DDU001020855 | AMEX60DDU001020855 |
| AMEX60DD032569 | TRIM54 |
| AMEX60DD010510 | LOC115081419[nr]\|KLHL20[hs] |
| AMEX60DDU001005084 | AMEX60DDU001005084 |
| AMEX60DD050160 | AMEX60DD050160 |
| AMEX60DDU001031468 | AMEX60DDU001031468 |
| AMEX60DD048006 | LIMS1 |
| AMEX60DD023390 | NCKAP1 |
| AMEX60DD048974 | ELF1 |
| AMEX60DDU001029877 | AMEX60DDU001029877 |
| AMEX60DD002999 | EBF2 |
| AMEX60DDU001018088 | AMEX60DDU001018088 |
| AMEX60DD016810 | LAMTOR2[nr] |
| AMEX60DD008034 | KLHDC10 |
| AMEX60DD055607 | HOXD3 |
| AMEX60DD038149 | AMEX60DD038149 |
| AMEX60DD043766 | KCMF1 |
| AMEX60DD025063 | SIPA1 |
| AMEX60DDU001020244 | AMEX60DDU001020244 |
| AMEX60DD018179 | LOC115099991[nr]\|NIBAN1[hs] |
| AMEX60DDU001040983 | AMEX60DDU001040983 |
| AMEX60DDU001002078 | XELAEV_18000510MG[nr] |
| AMEX60DDU001004525 | LOC102461666[nr] |

| | |
|---|---|
| AMEX60DD022557 | AMEX60DD022557 |
| AMEX60DD029668 | METTL7A.3.L[nr]\|METTL7A[hs] |
| AMEX60DDU001002004 | AMEX60DDU001002004 |
| AMEX60DD056773 | LOC114789697[nr]\|ZNF420[hs] |
| AMEX60DD014990 | LOC108699649[nr] |
| AMEX60DDU001022060 | AMEX60DDU001022060 |
| AMEX60DD028050 | LOC115094088[nr] |
| AMEX60DD047774 | RP2[nr] |
| AMEX60DD009777 | VPS25 |
| AMEX60DDU001004741 | TMCO1 |
| AMEX60DDU001037999 | AMEX60DDU001037999 |
| AMEX60DD024696 | EOD39_4743[nr] |
| AMEX60DDU001005143 | AMEX60DDU001005143 |
| AMEX60DD032928 | ENPP5 |
| AMEX60DD010021 | COASY |
| AMEX60DD014867 | LOC108699476[nr]\|EFNA3[hs] |
| AMEX60DD006175 | D9C73_028081[nr] |
| AMEX60DD048649 | AMEX60DD048649 |
| AMEX60DDU001024837 | AMEX60DDU001024837 |
| AMEX60DD033445 | XELAEV_18014680MG[nr] |
| AMEX60DD024613 | AMEX60DD024613 |
| AMEX60DD002690 | FAM168B |
| AMEX60DD004943 | AMEX60DD004943 |
| AMEX60DD033633 | SENP6 |
| AMEX60DDU001028268 | AMEX60DDU001028268 |
| AMEX60DDU001030520 | AMEX60DDU001030520 |
| AMEX60DD055371 | UNC80 |
| AMEX60DDU001006393 | LOC115573578[nr] |
| AMEX60DDU001025593 | AMEX60DDU001025593 |
| AMEX60DD045604 | GABRG1 |
| AMEX60DDU001004847 | LOC114595149[nr] |
| AMEX60DD036692 | LOC107106349[nr]\|ZNF268[hs] |
| AMEX60DDU001041003 | LOC115207110[nr] |
| AMEX60DDU001024953 | AMEX60DDU001024953 |
| AMEX60DDU001027262 | LOC115791283[nr] |
| AMEX60DDU001007197 | AMEX60DDU001007197 |
| AMEX60DD003288 | XRCC4 |
| AMEX60DDU001010971 | AMEX60DDU001010971 |
| AMEX60DD056461 | LOC113454832[nr]\|HCG_1782854[hs] |
| AMEX60DD011052 | LOC115459482[nr]\|ZFYVE21[hs] |
| AMEX60DDU001040331 | LOC114595149[nr] |
| AMEX60DD020614 | CCP110 |
| AMEX60DDU001019750 | AMEX60DDU001019750 |
| AMEX60DD030249 | LOC106836957[nr]\|PCDHGA2[hs] |
| AMEX60DD003140 | AMEX60DD003140 |

| | |
|---|---|
| AMEX60DDU001014438 | AMEX60DDU001014438 |
| AMEX60DDU001006656 | AMEX60DDU001006656 |
| AMEX60DD017314 | HSD17B14 |
| AMEX60DD007203 | AMEX60DD007203 |
| AMEX60DDU001022407 | AMEX60DDU001022407 |
| AMEX60DDU001014483 | LOC108802642[nr]\|HARBI1[hs] |
| AMEX60DDU001031530 | AMEX60DDU001031530 |
| AMEX60DDU001031513 | AMEX60DDU001031513 |
| AMEX60DD025424 | LOC115655586[nr]\|AHNAK[hs] |
| AMEX60DD001422 | PRNP[nr] |
| AMEX60DD051190 | RERE |
| AMEX60DD022985 | LOC114789697[nr] |
| AMEX60DDU001005439 | AMEX60DDU001005439 |
| AMEX60DDU001019056 | FLYWCH1[nr] |
| AMEX60DD023062 | PRDM9 |
| AMEX60DDU001036986 | AB205_0020800[nr] |
| AMEX60DDU001011869 | AMEX60DDU001011869 |
| AMEX60DDU001008194 | AMEX60DDU001008194 |
| AMEX60DD004290 | DR999_PMT03547[nr]\|CEMIP2[hs] |
| AMEX60DD008405 | NUP37 |
| AMEX60DDU001037528 | AMEX60DDU001037528 |
| AMEX60DD029064 | RUFY1 |
| AMEX60DDU001007149 | PARPI_0029192[nr] |
| AMEX60DDU001038099 | LOC106706602[nr] |
| AMEX60DD055359 | ITGB2 |
| AMEX60DD028336 | MKI67[nr] |
| AMEX60DD027622 | R3HDML |
| AMEX60DD047203 | AMEX60DD047203 |
| AMEX60DDU001024999 | AMEX60DDU001024999 |
| AMEX60DD020365 | AMEX60DD020365 |
| AMEX60DDU001033292 | LOC109045530[nr] |
| AMEX60DD024789 | AMEX60DD024789 |
| AMEX60DD033114 | AB205_0199010[nr]\|RPS25P6[hs] |
| AMEX60DD013571 | LOC112432775[nr] |
| AMEX60DDU001007053 | LOC111608691[nr]\|NAG13[hs] |
| AMEX60DDU001001229 | AMEX60DDU001001229 |
| AMEX60DDU001029475 | AMEX60DDU001029475 |
| AMEX60DDU001024125 | E1301_TTI023775[nr]\|LOC340211[hs] |
| AMEX60DD024649 | ZC3H4 |
| AMEX60DD023372 | AMEX60DD023372 |
| AMEX60DD033678 | AMEX60DD033678 |
| AMEX60DD011733 | RPS29 |
| AMEX60DD012962 | AMEX60DD012962 |
| AMEX60DD052855 | AMEX60DD052855 |
| AMEX60DDU001006133 | TSPAN11 |

| | |
| --- | --- |
| AMEX60DD014559 | VMAC |
| AMEX60DDU001014789 | AMEX60DDU001014789 |
| AMEX60DDU001018630 | AMEX60DDU001018630 |
| AMEX60DD017842 | AMEX60DD017842 |
| AMEX60DD002142 | LOC109109234[nr] |
| AMEX60DD054733 | DR999_PMT03632[nr]\|NLE1[hs] |
| AMEX60DD041749 | CFAP53 |
| AMEX60DDU001007339 | AMEX60DDU001007339 |
| AMEX60DD010811 | LOC110947839[nr]\|WDR46[hs] |
| AMEX60DDU001014484 | AMEX60DDU001014484 |
| AMEX60DD006380 | TMEM60 |
| AMEX60DDU001001162 | AMEX60DDU001001162 |
| AMEX60DDU001036421 | AMEX60DDU001036421 |
| AMEX60DDU001030404 | LOC111190061[nr] |
| AMEX60DD033315 | AMEX60DD033315 |
| AMEX60DDU001011001 | AMEX60DDU001011001 |
| AMEX60DDU001016224 | LOC112547415[nr] |
| AMEX60DDU001034674 | AMEX60DDU001034674 |
| AMEX60DD035799 | ISM1 |
| AMEX60DDU001041758 | AMEX60DDU001041758 |
| AMEX60DD019603 | AMEX60DD019603 |
| AMEX60DDU001000585 | TIMM9 |
| AMEX60DDU001012201 | LOC112545447[nr] |
| AMEX60DD044455 | AMEX60DD044455 |
| AMEX60DD029898 | RDH5 |
| AMEX60DDU001013130 | AMEX60DDU001013130 |
| AMEX60DD032261 | AMEX60DD032261 |
| AMEX60DD046595 | LOC114605696[nr]\|PRDM9[hs] |
| AMEX60DDU001026666 | AMEX60DDU001026666 |
| AMEX60DDU001017651 | AMEX60DDU001017651 |
| AMEX60DDU001015956 | AMEX60DDU001015956 |
| AMEX60DD027871 | AMEX60DD027871 |
| AMEX60DD056463 | LOC115489394[nr]\|ZNF84[hs] |
| AMEX60DD049206 | SOHLH2 |
| AMEX60DDU001037828 | AMEX60DDU001037828 |
| AMEX60DD032543 | GCKR[nr] |
| AMEX60DDU001036995 | LOC114595149[nr] |
| AMEX60DDU001026957 | AMEX60DDU001026957 |
| AMEX60DD017162 | LOC104141226[nr]\|BANP[hs] |
| AMEX60DDU001025055 | ROHU_010238[nr] |
| AMEX60DD043165 | CEMIP2 |
| AMEX60DD022398 | COL1A2 |
| AMEX60DD041849 | MTMR12 |
| AMEX60DD028058 | AMEX60DD028058 |
| AMEX60DD031382 | RNF213 |

| | |
| --- | --- |
| AMEX60DD001767 | PDCD10 |
| AMEX60DDU001001041 | LOC112546943[nr] |
| AMEX60DD001254 | AMEX60DD001254 |
| AMEX60DDU001022134 | AMEX60DDU001022134 |
| AMEX60DD014969 | DAZ[nr] |
| AMEX60DD055424 | AMEX60DD055424 |
| AMEX60DD007584 | DR999_PMT12646[nr]\|EPYC[hs] |
| AMEX60DDU001018503 | GSONMT00003985001[nr] |
| AMEX60DDU001034751 | AMEX60DDU001034751 |
| AMEX60DD045823 | PROM1 |
| AMEX60DDU001019519 | AMEX60DDU001019519 |
| AMEX60DD005792 | STK40 |
| AMEX60DDU001001352 | AMEX60DDU001001352 |
| AMEX60DDU001028242 | AMEX60DDU001028242 |
| AMEX60DDU001013773 | AMEX60DDU001013773 |
| AMEX60DDU001022277 | AMEX60DDU001022277 |
| AMEX60DDU001011772 | AMEX60DDU001011772 |
| AMEX60DDU001012928 | LOC115480987[nr] |
| AMEX60DDU001008492 | LOC106702273[nr] |
| AMEX60DDU001038855 | AMEX60DDU001038855 |
| AMEX60DD024940 | AMEX60DD024940 |
| AMEX60DD008217 | WIF1 |
| AMEX60DDU001003863 | LOC102461666[nr] |
| AMEX60DDU001038038 | LOC106705246[nr] |
| AMEX60DD040346 | LOC115472519[nr] |
| AMEX60DD056554 | LOC114789697[nr]\|ZNF585B[hs] |
| AMEX60DD011443 | ZNF410 |
| AMEX60DD053910 | AMEX60DD053910 |
| AMEX60DDU001016624 | AMEX60DDU001016624 |
| AMEX60DD031460 | ARL16[nr] |
| AMEX60DDU001039933 | AMEX60DDU001039933 |
| AMEX60DDU001005724 | AMEX60DDU001005724 |
| AMEX60DD027900 | LOC114595149[nr] |
| AMEX60DD013686 | CDC34 |
| AMEX60DD037351 | SLITRK2 |
| AMEX60DD013549 | ATP5F1D |
| AMEX60DD040251 | AMEX60DD040251 |
| AMEX60DDU001024472 | LOC112547415[nr] |
| AMEX60DD026924 | HRH3 |
| AMEX60DDU001039640 | AMEX60DDU001039640 |
| AMEX60DD051393 | AMEX60DD051393 |
| AMEX60DDU001036703 | PRDM9 |
| AMEX60DDU001036001 | AMEX60DDU001036001 |
| AMEX60DD012577 | AMEX60DD012577 |
| AMEX60DDU001000281 | LOC104564566[nr]\|ANKRD28[hs] |

| | |
| --- | --- |
| AMEX60DD036128 | LYPLAL1 |
| AMEX60DD024551 | AMEX60DD024551 |
| AMEX60DD011512 | LOC115477878[nr]\|PCMT1[hs] |
| AMEX60DDU001027513 | AMEX60DDU001027513 |
| AMEX60DDU001011872 | AMEX60DDU001011872 |
| AMEX60DDU001004891 | LOC114552212[nr] |
| AMEX60DD001787 | AMEX60DD001787 |
| AMEX60DD037637 | ZNF711 |
| AMEX60DDU001009535 | AMEX60DDU001009535 |
| AMEX60DD032177 | GPR108 |
| AMEX60DD028704 | KIAA1755 |
| AMEX60DDU001022352 | AMEX60DDU001022352 |
| AMEX60DD016903 | KIRREL1 |
| AMEX60DDU001001750 | AMEX60DDU001001750 |
| AMEX60DDU001005965 | CLHC1 |
| AMEX60DD051923 | CCSER2 |
| AMEX60DD005859 | PNKD |
| AMEX60DD050992 | WDR31 |
| AMEX60DD048604 | LOC112947594[nr]\|GPC6[hs] |
| AMEX60DDU001005735 | LOC102461666[nr] |
| AMEX60DDU001008091 | AMEX60DDU001008091 |
| AMEX60DDU001039624 | AMEX60DDU001039624 |
| AMEX60DD032997 | GCFC2 |
| AMEX60DD013049 | AMEX60DD013049 |
| AMEX60DDU001001052 | LOC107982642[nr] |
| AMEX60DD014799 | LOC115078619[nr]\|VPS72[hs] |
| AMEX60DDU001031950 | AMEX60DDU001031950 |
| AMEX60DD004020 | LOC112547415[nr] |
| AMEX60DDU001004283 | AMEX60DDU001004283 |
| AMEX60DD018174 | LOC108714500[nr] |
| AMEX60DD003893 | AMEX60DD003893 |
| AMEX60DD002910 | AMEX60DD002910 |
| AMEX60DD007692 | AMEX60DD007692 |
| AMEX60DDU001040219 | AMEX60DDU001040219 |
| AMEX60DD015606 | AMEX60DD015606 |
| AMEX60DDU001013195 | HNRNPA1[nr] |
| AMEX60DD051931 | AMEX60DD051931 |
| AMEX60DDU001034176 | LOC116059065[nr] |
| AMEX60DD054498 | CUX1 |
| AMEX60DD021015 | AMEX60DD021015 |
| AMEX60DDU001026621 | AMEX60DDU001026621 |
| AMEX60DD006382 | RSBN1L |
| AMEX60DDU001021088 | AMEX60DDU001021088 |
| AMEX60DDU001006351 | LOC115088534[nr]\|HARBI1[hs] |
| AMEX60DD038843 | AMEX60DD038843 |

| | |
|---|---|
| AMEX60DDU001021467 | AMEX60DDU001021467 |
| AMEX60DD054818 | AMEX60DD054818 |
| AMEX60DD031206 | AMEX60DD031206 |
| AMEX60DDU001016610 | AMEX60DDU001016610 |
| AMEX60DD024369 | TIMM50 |
| AMEX60DDU001040818 | AMEX60DDU001040818 |
| AMEX60DD010511 | DXO |
| AMEX60DD023670 | LOC100931381[nr]\|LOC107987099[hs] |
| AMEX60DDU001001767 | AMEX60DDU001001767 |
| AMEX60DDU001040573 | AMEX60DDU001040573 |
| AMEX60DDU001029705 | AMEX60DDU001029705 |
| AMEX60DDU001013513 | AMEX60DDU001013513 |
| AMEX60DD024458 | AMEX60DD024458 |
| AMEX60DDU001032808 | AMEX60DDU001032808 |
| AMEX60DDU001005946 | AMEX60DDU001005946 |
| AMEX60DDU001025850 | AMEX60DDU001025850 |
| AMEX60DD004184 | DET1 |
| AMEX60DDU001029484 | AMEX60DDU001029484 |
| AMEX60DDU001006298 | PARPI_0020992[nr] |
| AMEX60DDU001030847 | AMEX60DDU001030847 |
| AMEX60DDU001028418 | AMEX60DDU001028418 |
| AMEX60DD040168 | LAPTM4B.S[nr]\|LC27[hs] |
| AMEX60DD049754 | MOGAT2[nr]\|LOC220021[hs] |
| AMEX60DD038343 | LOC102685455[nr]\|COL21A1[hs] |
| AMEX60DD032299 | AMEX60DD032299 |
| AMEX60DDU001032532 | AMEX60DDU001032532 |
| AMEX60DDU001000497 | HMGXB3 |
| AMEX60DDU001032358 | LOC112543511[nr] |
| AMEX60DD049458 | LOC115370421[nr] |
| AMEX60DD056388 | LOC109283974[nr] |
| AMEX60DD042165 | AMEX60DD042165 |
| AMEX60DD017584 | LOC115466447[nr]\|ZNF544[hs] |
| AMEX60DDU001003865 | LOC112545207[nr] |
| AMEX60DDU001018418 | AMEX60DDU001018418 |
| AMEX60DDU001007514 | AMEX60DDU001007514 |
| AMEX60DDU001016529 | AMEX60DDU001016529 |
| AMEX60DD006248 | DMTF1 |
| AMEX60DD002377 | UBE2L3[nr] |
| AMEX60DDU001022948 | AMEX60DDU001022948 |
| AMEX60DD040000 | IMPA1 |
| AMEX60DDU001014342 | AMEX60DDU001014342 |
| AMEX60DDU001004410 | AMEX60DDU001004410 |
| AMEX60DD055883 | MBD5 |
| AMEX60DD004884 | TCP11L1 |
| AMEX60DDU001020870 | AMEX60DDU001020870 |

| | |
| --- | --- |
| AMEX60DDU001015269 | AMEX60DDU001015269 |
| AMEX60DD046239 | CDC25B |
| AMEX60DD045480 | AMEX60DD045480 |
| AMEX60DD000498 | POP5 |
| AMEX60DDU001024805 | AMEX60DDU001024805 |
| AMEX60DD038922 | LOC102446317[nr] |
| AMEX60DDU001017567 | DPX16_4352[nr] |
| AMEX60DDU001002410 | AMEX60DDU001002410 |
| AMEX60DDU001032773 | DPX16_9931[nr] |
| AMEX60DDU001041604 | AMEX60DDU001041604 |
| AMEX60DDU001021180 | AMEX60DDU001021180 |
| AMEX60DD012391 | LOC114789635[nr]\|ZSCAN2[hs] |
| AMEX60DD027946 | EGR1 |
| AMEX60DD030804 | AMEX60DD030804 |
| AMEX60DDU001009530 | HGFAC[nr] |
| AMEX60DD051790 | SUPV3L1 |
| AMEX60DDU001006099 | AMEX60DDU001006099 |
| AMEX60DD012548 | LOC114581760[nr]\|DNAJC3[hs] |
| AMEX60DD014216 | AMEX60DD014216 |
| AMEX60DD041039 | MAPK15 |
| AMEX60DDU001011240 | AMEX60DDU001011240 |
| AMEX60DDU001002033 | AMEX60DDU001002033 |
| AMEX60DD016486 | ISOC2 |
| AMEX60DD038438 | AMEX60DD038438 |
| AMEX60DD006145 | AMEX60DD006145 |
| AMEX60DDU001003740 | STX2 |
| AMEX60DD056801 | LOC114789635[nr]\|ZNF420[hs] |
| AMEX60DDU001039007 | AMEX60DDU001039007 |
| AMEX60DDU001008469 | AMEX60DDU001008469 |
| AMEX60DD033627 | COL12A1[hs] |
| AMEX60DD012990 | ZNHIT1 |
| AMEX60DD029799 | TNS2 |
| AMEX60DDU001041703 | AMEX60DDU001041703 |
| AMEX60DDU001030184 | AMEX60DDU001030184 |
| AMEX60DDU001033536 | AMEX60DDU001033536 |
| AMEX60DDU001038799 | LOC113009464[nr] |
| AMEX60DDU001041485 | AMEX60DDU001041485 |
| AMEX60DD034709 | CENPW |
| AMEX60DDU001039804 | AMEX60DDU001039804 |
| AMEX60DDU001040761 | AMEX60DDU001040761 |
| AMEX60DDU001000306 | AMEX60DDU001000306 |
| AMEX60DD034054 | SNX3[nr] |
| AMEX60DD043185 | AMEX60DD043185 |
| AMEX60DD030005 | ATG101 |
| AMEX60DD045184 | LOC112628543[nr]\|RPS3A[hs] |

| | |
|---|---|
| AMEX60DDU001021877 | PARPI_0017653[nr] |
| AMEX60DDU001032689 | LOC115468190[nr]\|TRIM39-RPP21[hs] |
| AMEX60DDU001028762 | PARPI_0022473[nr] |
| AMEX60DDU001033908 | LOC109111278[nr] |
| AMEX60DD047574 | LOC111772992[nr] |
| AMEX60DDU001005983 | TERT |
| AMEX60DD031331 | CEP131 |
| AMEX60DD053730 | LOC115074560[nr] |
| AMEX60DD037131 | TMEM164 |
| AMEX60DDU001001765 | LOC114568658[nr] |
| AMEX60DD055702 | CIR1 |
| AMEX60DDU001039446 | DCAF7 |
| AMEX60DDU001003432 | AMEX60DDU001003432 |
| AMEX60DDU001035788 | POL[nr] |
| AMEX60DD015107 | LOC111650550[nr]\|RPS8[hs] |
| AMEX60DDU001038456 | AMEX60DDU001038456 |
| AMEX60DD030246 | LOC115079990[nr]\|PCDHGA6[hs] |
| AMEX60DDU001000740 | AMEX60DDU001000740 |
| AMEX60DD045890 | LOC103553658[nr]\|STK32B[hs] |
| AMEX60DD024434 | EHD2 |
| AMEX60DDU001005991 | AMEX60DDU001005991 |
| AMEX60DD041433 | SPAG8[nr] |
| AMEX60DDU001024894 | AMEX60DDU001024894 |
| AMEX60DD012223 | FAM177A1 |
| AMEX60DDU001036597 | AMEX60DDU001036597 |
| AMEX60DDU001040957 | AMEX60DDU001040957 |
| AMEX60DD040868 | LOC107106186[nr]\|ZNF268[hs] |
| AMEX60DDU001021045 | AMEX60DDU001021045 |
| AMEX60DDU001034318 | AMEX60DDU001034318 |
| AMEX60DDU001001666 | LOC115079566[nr]\|ACSBG1[hs] |
| AMEX60DD015164 | AMEX60DD015164 |
| AMEX60DDU001027088 | AMEX60DDU001027088 |
| AMEX60DD021517 | HBG2[hs] |
| AMEX60DD034308 | LOC112543511[nr] |
| AMEX60DDU001013593 | LOC113097480[nr] |
| AMEX60DD009565 | EMC9 |
| AMEX60DD010903 | PSMB8 |
| AMEX60DD006595 | RMND1 |
| AMEX60DD053743 | DIXDC1 |
| AMEX60DDU001033048 | LOC106702022[nr]\|ENV[hs] |
| AMEX60DD025949 | GID4 |
| AMEX60DDU001014653 | AMEX60DDU001014653 |
| AMEX60DD040659 | AB205_0097130[nr]\|THEM6[hs] |
| AMEX60DD022623 | AMEX60DD022623 |
| AMEX60DD005701 | ZNF593 |

| | |
|---|---|
| AMEX60DD000228 | AMEX60DD000228 |
| AMEX60DDU001004619 | AMEX60DDU001004619 |
| AMEX60DDU001008631 | LOC115467692[nr] |
| AMEX60DDU001029001 | AMEX60DDU001029001 |
| AMEX60DD014748 | SETDB1 |
| AMEX60DD006008 | CSMD2 |
| AMEX60DD037247 | AMEX60DD037247 |
| AMEX60DD010260 | CWC25 |
| AMEX60DD044349 | AMEX60DD044349 |
| AMEX60DD016283 | LOC115088534[nr]\|HARBI1[hs] |
| AMEX60DD041754 | SKA1 |
| AMEX60DD029311 | IFT27 |
| AMEX60DD010660 | AMEX60DD010660 |
| AMEX60DDU001028746 | AMEX60DDU001028746 |
| AMEX60DD014000 | AMEX60DD014000 |
| AMEX60DDU001026364 | AMEX60DDU001026364 |
| AMEX60DDU001011062 | AMEX60DDU001011062 |
| AMEX60DD003776 | TM2D3 |
| AMEX60DD036404 | AMEX60DD036404 |
| AMEX60DD028951 | SEC24A |
| AMEX60DD038317 | LOC101564817[nr]\|FLJ45337[hs] |
| AMEX60DD032115 | EOD39_11362[nr]\|LOC105374299[hs] |
| AMEX60DDU001041482 | AMEX60DDU001041482 |
| AMEX60DD019299 | AMEX60DD019299 |
| AMEX60DDU001023183 | AMEX60DDU001023183 |
| AMEX60DD002513 | TTI2 |
| AMEX60DD031420 | TIMP2 |
| AMEX60DDU001037685 | AMEX60DDU001037685 |
| AMEX60DDU001002621 | LOC115825445[nr] |
| AMEX60DD049875 | LOC115468331[nr]\|LOC100133315[hs] |
| AMEX60DDU001004118 | AMEX60DDU001004118 |
| AMEX60DD052906 | LOC102734043[nr]\|BTRC[hs] |
| AMEX60DDU001007590 | AMEX60DDU001007590 |
| AMEX60DD054880 | SARM1 |
| AMEX60DD054524 | NLK |
| AMEX60DD020099 | AMEX60DD020099 |
| AMEX60DD016203 | AMEX60DD016203 |
| AMEX60DDU001003645 | AMEX60DDU001003645 |
| AMEX60DDU001015466 | AMEX60DDU001015466 |
| AMEX60DD018466 | LOC114569086[nr] |
| AMEX60DD020716 | LOC114569086[nr] |
| AMEX60DD023637 | LOC114569086[nr] |
| AMEX60DD030165 | LOC114569086[nr] |
| AMEX60DDU001028506 | XELAEV_18000510MG[nr] |
| AMEX60DD048254 | CDC16 |

| | |
|---|---|
| AMEX60DD020021 | IPO13 |
| AMEX60DD029572 | MFSD5 |
| AMEX60DDU001009055 | AMEX60DDU001009055 |
| AMEX60DD043997 | LOC115461127[nr] |
| AMEX60DD016566 | RPL18 |
| AMEX60DD025589 | AMEX60DD025589 |
| AMEX60DDU001000130 | D9C73_028124[nr] |
| AMEX60DDU001011828 | AMEX60DDU001011828 |
| AMEX60DD036109 | AMEX60DD036109 |
| AMEX60DD000665 | GPN3.L[nr]\|GPN3[hs] |
| AMEX60DDU001004269 | AMEX60DDU001004269 |
| AMEX60DDU001036780 | LOC108922846[nr]\|UGDH[hs] |
| AMEX60DDU001032787 | AMEX60DDU001032787 |
| AMEX60DDU001012887 | AMEX60DDU001012887 |
| AMEX60DDU001014049 | AMEX60DDU001014049 |
| AMEX60DDU001008267 | E1301_TTI013651[nr] |
| AMEX60DDU001029686 | AMEX60DDU001029686 |
| AMEX60DDU001036709 | AMEX60DDU001036709 |
| AMEX60DDU001005509 | PRPF38A |
| AMEX60DD044987 | MMAA[nr] |
| AMEX60DD001739 | GPR160 |
| AMEX60DDU001016613 | AMEX60DDU001016613 |
| AMEX60DDU001003416 | LOC109529352[nr] |
| AMEX60DDU001019831 | DPX16_12726[nr] |
| AMEX60DD015678 | LOC115799917[nr] |
| AMEX60DD034376 | LOC106732794[nr] |
| AMEX60DD042531 | TMEM161B |
| AMEX60DDU001027221 | AMEX60DDU001027221 |
| AMEX60DDU001029576 | AMEX60DDU001029576 |
| AMEX60DD011359 | WDR20 |
| AMEX60DD048973 | SUGT1 |
| AMEX60DD002584 | AMEX60DD002584 |
| AMEX60DDU001014665 | AMEX60DDU001014665 |
| AMEX60DDU001038926 | AMEX60DDU001038926 |
| AMEX60DD028644 | EPB41L1 |
| AMEX60DDU001019954 | AMEX60DDU001019954 |
| AMEX60DDU001034502 | AMEX60DDU001034502 |
| AMEX60DD047560 | CCDC181 |
| AMEX60DD003756 | CEP152 |
| AMEX60DD009153 | CHIT1[nr]\|CHIA[hs] |
| AMEX60DD005500 | EPB41 |
| AMEX60DD032172 | GTF2F1 |
| AMEX60DD039037 | AMEX60DD039037 |
| AMEX60DDU001002974 | LOC116153375[nr] |
| AMEX60DDU001012892 | AMEX60DDU001012892 |

| | |
| --- | --- |
| AMEX60DDU001040130 | AMEX60DDU001040130 |
| AMEX60DD003721 | AP4E1 |
| AMEX60DD054058 | MIS12 |
| AMEX60DDU001025121 | PTTG1 |
| AMEX60DDU001009685 | E1301_TTI023775[nr] |
| AMEX60DD014290 | LOC115480939[nr]\|RXFP3[hs] |
| AMEX60DDU001000203 | AMEX60DDU001000203 |
| AMEX60DD020125 | AMEX60DD020125 |
| AMEX60DDU001009641 | AMEX60DDU001009641 |
| AMEX60DD004269 | LOC112547415[nr] |
| AMEX60DDU001033682 | UY3_00081[nr] |
| AMEX60DD002756 | LOC115077627[nr]\|CASR[hs] |
| AMEX60DD012481 | AMEX60DD012481 |
| AMEX60DDU001009394 | AMEX60DDU001009394 |
| AMEX60DD023050 | LOC103211292[nr]\|ZNF300[hs] |
| AMEX60DD034875 | AMEX60DD034875 |
| AMEX60DD048351 | LOC115094268[nr]\|ZNF528[hs] |
| AMEX60DD015828 | TENT4B |
| AMEX60DDU001016179 | AMEX60DDU001016179 |
| AMEX60DD053295 | PLEKHA1 |
| AMEX60DD013590 | WDR18 |
| AMEX60DDU001014565 | AMEX60DDU001014565 |
| AMEX60DD022045 | EIF1B |
| AMEX60DDU001020745 | LOC115472519[nr] |
| AMEX60DD045175 | LOC101361956[nr]\|PPID[hs] |
| AMEX60DD001083 | FBXO21 |
| AMEX60DD003294 | LOC115159831[nr]\|ZNF710[hs] |
| AMEX60DDU001007809 | AMEX60DDU001007809 |
| AMEX60DDU001036698 | AMEX60DDU001036698 |
| AMEX60DD012806 | MPDU1 |
| AMEX60DD001019 | LOC108184914[nr]\|RITA1[hs] |
| AMEX60DD001345 | DDX56 |
| AMEX60DD026838 | ZNF384 |
| AMEX60DDU001024187 | AMEX60DDU001024187 |
| AMEX60DDU001003467 | AMEX60DDU001003467 |
| AMEX60DD000501 | LOC110406354[nr] |
| AMEX60DDU001016048 | PARPI_0007353[nr] |
| AMEX60DDU001012289 | LOC106511743[nr] |
| AMEX60DDU001004732 | AMEX60DDU001004732 |
| AMEX60DDU001022746 | AMEX60DDU001022746 |
| AMEX60DD051956 | OPN4 |
| AMEX60DD031012 | LOC109933499[nr]\|COX11[hs] |
| AMEX60DDU001029459 | LOC115080906[nr] |
| AMEX60DD050584 | EI555_012300[nr]\|FBXW2[hs] |
| AMEX60DD014745 | ARNT |

| | |
|---|---|
| AMEX60DD003712 | AMEX60DD003712 |
| AMEX60DDU001022064 | AMEX60DDU001022064 |
| AMEX60DD017424 | LENG1.L[nr]\|LENG1[hs] |
| AMEX60DDU001010666 | AMEX60DDU001010666 |
| AMEX60DD026725 | LOC115457684[nr]\|A2ML1[hs] |
| AMEX60DD040882 | LOC102837613[nr]\|LOC90346[hs] |
| AMEX60DD037732 | AMEX60DD037732 |
| AMEX60DDU001009669 | LOC112545154[nr] |
| AMEX60DDU001012920 | AMEX60DDU001012920 |
| AMEX60DD008725 | OARD1 |
| AMEX60DD050144 | AMEX60DD050144 |
| AMEX60DD034825 | KMO |
| AMEX60DDU001041293 | AMEX60DDU001041293 |
| AMEX60DD016136 | TECTA.2.S[nr]\|TECTA[hs] |
| AMEX60DDU001029563 | RPL18A |
| AMEX60DD048496 | AMEX60DD048496 |
| AMEX60DD037766 | DRP2 |
| AMEX60DDU001031753 | AMEX60DDU001031753 |
| AMEX60DD000582 | SBNO1 |
| AMEX60DD015590 | AMEX60DD015590 |
| AMEX60DDU001042141 | LOC104942223[nr] |
| AMEX60DD046470 | LOC108415789[nr]\|ZNF484[hs] |
| AMEX60DD049741 | LOC105357518[nr] |
| AMEX60DD001134 | AMEX60DD001134 |
| AMEX60DDU001002771 | AMEX60DDU001002771 |
| AMEX60DD034868 | GINM1 |
| AMEX60DDU001028047 | AMEX60DDU001028047 |
| AMEX60DDU001007095 | LTN1 |
| AMEX60DDU001034757 | CIB84_016208[nr]\|LIN54[hs] |
| AMEX60DD008379 | NT5DC3 |
| AMEX60DD014657 | CTU1 |
| AMEX60DDU001034389 | AMEX60DDU001034389 |
| AMEX60DD042758 | APC |
| AMEX60DD027989 | TBC1D10B |
| AMEX60DD003055 | AMEX60DD003055 |
| AMEX60DDU001035592 | RTL1[hs] |
| AMEX60DDU001025226 | LOC102444972[nr] |
| AMEX60DD052904 | RPS20 |
| AMEX60DDU001018789 | LOC108718530[nr] |
| AMEX60DDU001013615 | AMEX60DDU001013615 |
| AMEX60DD049074 | KCTD4 |
| AMEX60DDU001013026 | AMEX60DDU001013026 |
| AMEX60DDU001008451 | AMEX60DDU001008451 |
| AMEX60DD025259 | NRXN2 |
| AMEX60DDU001016913 | AMEX60DDU001016913 |

| | |
| --- | --- |
| AMEX60DDU001003363 | LOC103478895[nr] |
| AMEX60DD004826 | DKK3 |
| AMEX60DD054434 | ACY3[nr] |
| AMEX60DD003350 | FURIN |
| AMEX60DD023128 | NEK4 |
| AMEX60DD035313 | AMEX60DD035313 |
| AMEX60DD035314 | AMEX60DD035314 |
| AMEX60DD038503 | NHLRC1 |
| AMEX60DDU001000880 | LOC101166204[nr]\|LOC105373926[hs] |
| AMEX60DDU001000823 | AMEX60DDU001000823 |
| AMEX60DDU001007688 | AMEX60DDU001007688 |
| AMEX60DD020874 | PGP |
| AMEX60DDU001006964 | PEBP4 |
| AMEX60DD027498 | LOC115097003[nr]\|RGS9BP[hs] |
| AMEX60DD046333 | LOC113429294[nr]\|ADAM12[hs] |
| AMEX60DD008354 | ARL1 |
| AMEX60DDU001014546 | XELAEV_18045817MG[nr] |
| AMEX60DDU001013710 | AMEX60DDU001013710 |
| AMEX60DDU001009795 | AMEX60DDU001009795 |
| AMEX60DD038277 | CDYL |
| AMEX60DD039420 | DLGAP1 |
| AMEX60DD047630 | LOC106586796[nr]\|RPL8[hs] |
| AMEX60DDU001020267 | AMEX60DDU001020267 |
| AMEX60DD002733 | AMMECR1L |
| AMEX60DD038509 | AMEX60DD038509 |
| AMEX60DDU001000178 | AMEX60DDU001000178 |
| AMEX60DDU001040056 | AMEX60DDU001040056 |
| AMEX60DDU001002318 | TUT7 |
| AMEX60DDU001013254 | PARPI_0009050[nr] |
| AMEX60DDU001028224 | AMEX60DDU001028224 |
| AMEX60DDU001039294 | AMEX60DDU001039294 |
| AMEX60DDU001021374 | AMEX60DDU001021374 |
| AMEX60DDU001028864 | AMEX60DDU001028864 |
| AMEX60DDU001017144 | AMEX60DDU001017144 |
| AMEX60DD024238 | LOC108701822[nr] |
| AMEX60DD027517 | PCIF1 |
| AMEX60DD035278 | AMEX60DD035278 |
| AMEX60DD008141 | AMEX60DD008141 |
| AMEX60DD036847 | LOC108785582[nr] |
| AMEX60DDU001033078 | AMEX60DDU001033078 |
| AMEX60DDU001028632 | AMEX60DDU001028632 |
| AMEX60DD033353 | PXDN[nr] |
| AMEX60DDU001039936 | AMEX60DDU001039936 |
| AMEX60DDU001006377 | LOC100491442[nr]\|HARBI1[hs] |
| AMEX60DD055217 | CAVIN2 |

| | |
|---|---|
| AMEX60DD054172 | CLIP2 |
| AMEX60DD021715 | LOC103892985[nr]\|RPL17[hs] |
| AMEX60DDU001042083 | AMEX60DDU001042083 |
| AMEX60DD002146 | AMEX60DD002146 |
| AMEX60DDU001026983 | AMEX60DDU001026983 |
| AMEX60DD020096 | LOC101594800[nr]\|ZNF84[hs] |
| AMEX60DD008513 | ZNF219[nr]\|ZNF536[hs] |
| AMEX60DDU001003113 | AMEX60DDU001003113 |
| AMEX60DDU001034662 | AMEX60DDU001034662 |
| AMEX60DD000906 | MORC2 |
| AMEX60DD001807 | TRIM59 |
| AMEX60DD056654 | LOC114022492[nr]\|ZNF551[hs] |
| AMEX60DDU001036157 | AMEX60DDU001036157 |
| AMEX60DDU001013319 | AMEX60DDU001013319 |
| AMEX60DD027422 | DPM1 |
| AMEX60DD019945 | NASP[nr] |
| AMEX60DDU001042188 | LOC112547415[nr] |
| AMEX60DD013254 | AMEX60DD013254 |
| AMEX60DDU001004072 | AB205_0020800[nr] |
| AMEX60DDU001037304 | AMEX60DDU001037304 |
| AMEX60DDU001039424 | AMEX60DDU001039424 |
| AMEX60DD033786 | SNX14 |
| AMEX60DDU001033257 | AMEX60DDU001033257 |
| AMEX60DD025325 | KCNK4[nr] |
| AMEX60DD014782 | SEMA6C[nr]\|SEMA6D[hs] |
| AMEX60DD017636 | AMEX60DD017636 |
| AMEX60DDU001002265 | PARPI_0014898[nr] |
| AMEX60DD018095 | LOC115075845[nr]\|CEACAM5[hs] |
| AMEX60DD045325 | LOC112543511[nr] |
| AMEX60DDU001024308 | LOC115094109[nr] |
| AMEX60DD026664 | AMEX60DD026664 |
| AMEX60DDU001039605 | UY3_02193[nr] |
| AMEX60DD025404 | AMEX60DD025404 |
| AMEX60DD017851 | SLC12A3 |
| AMEX60DD051202 | LOC109925375[nr]\|KLHL17[hs] |
| AMEX60DDU001016262 | AMEX60DDU001016262 |
| AMEX60DDU001008730 | AMEX60DDU001008730 |
| AMEX60DD028684 | LLAP_15462[nr]\|BLCAP[hs] |
| AMEX60DDU001017614 | LOC101839988[nr]\|DOP1A[hs] |
| AMEX60DD038851 | OTULINL |
| AMEX60DD047306 | GSONMT00028936001[nr]\|OLIG2[hs] |
| AMEX60DDU001006456 | AMEX60DDU001006456 |
| AMEX60DD019379 | EFCAB7 |
| AMEX60DD017249 | LOC112108572[nr]\|GSE1[hs] |
| AMEX60DD019250 | CRYZ |

| | |
|---|---|
| AMEX60DDU001026109 | AMEX60DDU001026109 |
| AMEX60DD023876 | SLC25A26 |
| AMEX60DD000819 | DR999_PMT02416[nr] |
| AMEX60DD008512 | AMEX60DD008512 |
| AMEX60DDU001014274 | E1301_TTI003913[nr] |
| AMEX60DDU001026238 | AMEX60DDU001026238 |
| AMEX60DD021611 | AMEX60DD021611 |
| AMEX60DD034918 | AGPAT4 |
| AMEX60DD031574 | LOC115085683[nr]\|TRIM39[hs] |
| AMEX60DDU001001251 | RPS3[hs] |
| AMEX60DDU001028821 | AMEX60DDU001028821 |
| AMEX60DD012968 | GIGYF1[nr]\|GIGYF2[hs] |
| AMEX60DDU001009895 | IP6K3[nr] |
| AMEX60DDU001033566 | AMEX60DDU001033566 |
| AMEX60DDU001033565 | AMEX60DDU001033565 |
| AMEX60DD020645 | SMIM7 |
| AMEX60DD028364 | LOC102365031[nr]\|POLDIP2[hs] |
| AMEX60DD024200 | TRAIP[nr]\|CAMKV[hs] |
| AMEX60DDU001018940 | GDAP1.L[nr]\|GDAP1[hs] |
| AMEX60DD043279 | AMEX60DD043279 |
| AMEX60DDU001026177 | AMEX60DDU001026177 |
| AMEX60DD046436 | LOC115087755[nr] |
| AMEX60DDU001037075 | AMEX60DDU001037075 |
| AMEX60DDU001003938 | LOC112543511[nr] |
| AMEX60DD001108 | AMEX60DD001108 |
| AMEX60DDU001037274 | AMEX60DDU001037274 |
| AMEX60DD017296 | AMEX60DD017296 |
| AMEX60DD041875 | AMEX60DD041875 |
| AMEX60DD038173 | PDIA4 |
| AMEX60DD011772 | LOC115090119[nr]\|COX7A2L[hs] |
| AMEX60DD000108 | MMP17[hs] |
| AMEX60DD043867 | AMEX60DD043867 |
| AMEX60DD015762 | LOC115418094[nr]\|LOC105373926[hs] |
| AMEX60DDU001015279 | AMEX60DDU001015279 |
| AMEX60DD018865 | LOC112124477[nr]\|SAMD13[hs] |
| AMEX60DD035851 | CHAC2 |
| AMEX60DD054410 | RASL10B |
| AMEX60DDU001035636 | AMEX60DDU001035636 |
| AMEX60DDU001038961 | AMEX60DDU001038961 |
| AMEX60DD000702 | AMEX60DD000702 |
| AMEX60DDU001013279 | AMEX60DDU001013279 |
| AMEX60DD019889 | AMEX60DD019889 |
| AMEX60DD027288 | AMEX60DD027288 |
| AMEX60DDU001009269 | AMEX60DDU001009269 |
| AMEX60DD017024 | SNTB2 |

| | |
| --- | --- |
| AMEX60DDU001027821 | D4764_0190140[nr] |
| AMEX60DDU001009401 | AMEX60DDU001009401 |
| AMEX60DDU001004760 | UCHL5 |
| AMEX60DDU001040410 | AMEX60DDU001040410 |
| AMEX60DD040872 | AMEX60DD040872 |
| AMEX60DD009630 | LOC115088534[nr]\|HARBI1[hs] |
| AMEX60DDU001023839 | LOC102461666[nr] |
| AMEX60DD034385 | MYCT1 |
| AMEX60DD018256 | RPL18A |
| AMEX60DD015265 | AMEX60DD015265 |
| AMEX60DDU001016222 | PARPI_0003725[nr] |
| AMEX60DDU001026715 | LOC112842973[nr] |
| AMEX60DD015095 | AMEX60DD015095 |
| AMEX60DD056576 | AMEX60DD056576 |
| AMEX60DDU001000450 | AMEX60DDU001000450 |
| AMEX60DDU001018930 | AMEX60DDU001018930 |
| AMEX60DDU001010734 | PARPI_0009705[nr] |
| AMEX60DD049079 | DR999_PMT00279[nr]\|GPALPP1[hs] |
| AMEX60DDU001020196 | LOC112545154[nr] |
| AMEX60DDU001016154 | LOC102461666[nr] |
| AMEX60DDU001004807 | AMEX60DDU001004807 |
| AMEX60DDU001018774 | AMEX60DDU001018774 |
| AMEX60DDU001020922 | AMEX60DDU001020922 |
| AMEX60DD028167 | AMEX60DD028167 |
| AMEX60DDU001014205 | ROHU_016906[nr] |
| AMEX60DDU001027805 | LOC114595149[nr] |
| AMEX60DD038823 | CDH18 |
| AMEX60DD028653 | IFT52 |
| AMEX60DDU001006395 | LOC106702273[nr] |
| AMEX60DD001075 | D4764_17G0000900[nr] |
| AMEX60DD030682 | AMEX60DD030682 |
| AMEX60DDU001015168 | LOC112138718[nr]\|TMEM161B[hs] |
| AMEX60DDU001018011 | AMEX60DDU001018011 |
| AMEX60DD002711 | AMEX60DD002711 |
| AMEX60DD049752 | DGAT2 |
| AMEX60DDU001004524 | LOC115087006[nr] |
| AMEX60DDU001025409 | AMEX60DDU001025409 |
| AMEX60DDU001037575 | AMEX60DDU001037575 |
| AMEX60DD054868 | ALDOC[hs] |
| AMEX60DD028220 | LOC108702355[nr]\|TRIM69[hs] |
| AMEX60DDU001032433 | LOC115374818[nr] |
| AMEX60DDU001015842 | AMEX60DDU001015842 |
| AMEX60DD035153 | NT5DC1.S[nr]\|NT5DC1[hs] |
| AMEX60DDU001007825 | AMEX60DDU001007825 |
| AMEX60DD018036 | ARHGEF1 |

| | |
|---|---|
| AMEX60DD008781 | FANCE[nr] |
| AMEX60DDU001008466 | AMEX60DDU001008466 |
| AMEX60DDU001023211 | AMEX60DDU001023211 |
| AMEX60DD053908 | AMEX60DD053908 |
| AMEX60DD021936 | CBX3.S[nr] |
| AMEX60DD028415 | DR999_PMT22127[nr] |
| AMEX60DDU001011878 | AMEX60DDU001011878 |
| AMEX60DDU001023185 | AMEX60DDU001023185 |
| AMEX60DD047321 | AMEX60DD047321 |
| AMEX60DD050325 | DOLPP1 |
| AMEX60DDU001017765 | D9C73_028124[nr] |
| AMEX60DD034309 | SOD2 |
| AMEX60DD047487 | ROBO2 |
| AMEX60DD046288 | RAB11FIP5 |
| AMEX60DD023710 | ACTR8 |
| AMEX60DD038341 | AMEX60DD038341 |
| AMEX60DDU001017320 | AMEX60DDU001017320 |
| AMEX60DD053129 | AMEX60DD053129 |
| AMEX60DD000574 | LOC116219103[nr] |
| AMEX60DD019737 | LOC115082036[nr]\|CYP4B1[hs] |
| AMEX60DDU001035471 | AMEX60DDU001035471 |
| AMEX60DD003308 | AMEX60DD003308 |
| AMEX60DD003216 | AMEX60DD003216 |
| AMEX60DD010770 | LOC115081179[nr]\|FLOT1[hs] |
| AMEX60DDU001041700 | AMEX60DDU001041700 |
| AMEX60DD044686 | AMEX60DD044686 |
| AMEX60DDU001037502 | LOC110438797[nr] |
| AMEX60DD050203 | AMEX60DD050203 |
| AMEX60DD055979 | LOC109377195[nr]\|MGAT5[hs] |
| AMEX60DD018427 | LOC109625906[nr] |
| AMEX60DD015089 | AMEX60DD015089 |
| AMEX60DD037008 | CXORF56 |
| AMEX60DDU001012300 | LOC106705746[nr] |
| AMEX60DDU001023133 | AMEX60DDU001023133 |
| AMEX60DDU001035109 | AMEX60DDU001035109 |
| AMEX60DDU001007757 | AMEX60DDU001007757 |
| AMEX60DDU001021040 | AMEX60DDU001021040 |
| AMEX60DDU001003328 | AMEX60DDU001003328 |
| AMEX60DD053414 | AMEX60DD053414 |
| AMEX60DDU001036032 | AMEX60DDU001036032 |
| AMEX60DD055673 | ITGA6[nr] |
| AMEX60DD032648 | AMEX60DD032648 |
| AMEX60DDU001034080 | AMEX60DDU001034080 |
| AMEX60DDU001012268 | AMEX60DDU001012268 |
| AMEX60DDU001027012 | AMEX60DDU001027012 |

| | |
| --- | --- |
| AMEX60DDU001026274 | AMEX60DDU001026274 |
| AMEX60DD055801 | BAZ2B |
| AMEX60DDU001026354 | AMEX60DDU001026354 |
| AMEX60DDU001007523 | LOC108286423[nr]\|ZNF507[hs] |
| AMEX60DDU001004975 | LOC106702552[nr] |
| AMEX60DDU001016844 | AMEX60DDU001016844 |
| AMEX60DDU001004535 | AMEX60DDU001004535 |
| AMEX60DDU001033584 | LOC115471062[nr] |
| AMEX60DD026331 | ZNF25 |
| AMEX60DDU001040243 | AMEX60DDU001040243 |
| AMEX60DDU001022622 | AMEX60DDU001022622 |
| AMEX60DD032731 | PTK2B |
| AMEX60DD027832 | TSPAN17[nr] |
| AMEX60DD029614 | TSFM |
| AMEX60DDU001010533 | AMEX60DDU001010533 |
| AMEX60DD031969 | AMEX60DD031969 |
| AMEX60DDU001034371 | LOC108698892[nr] |
| AMEX60DD027165 | AMEX60DD027165 |
| AMEX60DDU001019158 | AMEX60DDU001019158 |
| AMEX60DD050774 | AMEX60DD050774 |
| AMEX60DD017176 | JPH3 |
| AMEX60DDU001013121 | AMEX60DDU001013121 |
| AMEX60DD051503 | EIF4G3 |
| AMEX60DDU001031995 | AMEX60DDU001031995 |
| AMEX60DDU001007631 | IP6K3[nr] |
| AMEX60DDU001026681 | LOC102462795[nr] |
| AMEX60DD036348 | LOC113746826[nr] |
| AMEX60DD009058 | RBBP5 |
| AMEX60DDU001004032 | AMEX60DDU001004032 |
| AMEX60DD025511 | PHF8 |
| AMEX60DD018156 | LOC101033949[nr]\|UQCRB[hs] |
| AMEX60DD006142 | MACF1 |
| AMEX60DD028777 | DPYSL3 |
| AMEX60DD016154 | AMEX60DD016154 |
| AMEX60DD024833 | AMEX60DD024833 |
| AMEX60DDU001015173 | UY3_00081[nr] |
| AMEX60DD022810 | AMEX60DD022810 |
| AMEX60DDU001038699 | LOC102461666[nr] |
| AMEX60DDU001010502 | AMEX60DDU001010502 |
| AMEX60DDU001000263 | AMEX60DDU001000263 |
| AMEX60DDU001024396 | AMEX60DDU001024396 |
| AMEX60DDU001019676 | AMEX60DDU001019676 |
| AMEX60DD011829 | SAV1 |
| AMEX60DD022324 | UMAD1 |
| AMEX60DD017207 | LOC115459666[nr]\|MGC25024[hs] |

| | |
|---|---|
| AMEX60DD005095 | TFIP11 |
| AMEX60DD009888 | LOC107397382[nr]\|FAM200A[hs] |
| AMEX60DD009253 | KCNC4 |
| AMEX60DD030264 | HARS2.L[nr] |
| AMEX60DDU001031891 | AMEX60DDU001031891 |
| AMEX60DD029463 | NCKAP1L |
| AMEX60DD051656 | NPFFR1 |
| AMEX60DDU001038324 | AMEX60DDU001038324 |
| AMEX60DD022144 | CROT[nr] |
| AMEX60DD052119 | AMEX60DD052119 |
| AMEX60DDU001038155 | UY3_10192[nr] |
| AMEX60DDU001017757 | AMEX60DDU001017757 |
| AMEX60DDU001001479 | PARPI_0016114[nr] |
| AMEX60DD042280 | PIK3R1 |
| AMEX60DDU001036667 | AMEX60DDU001036667 |
| AMEX60DD012408 | LOC114789635[nr]\|ZNF420[hs] |
| AMEX60DD013726 | AMEX60DD013726 |
| AMEX60DD043034 | PRXL2C |
| AMEX60DD030784 | JMJD6 |
| AMEX60DDU001040569 | AMEX60DDU001040569 |
| AMEX60DDU001003223 | AMEX60DDU001003223 |
| AMEX60DDU001002544 | AMEX60DDU001002544 |
| AMEX60DDU001034290 | AMEX60DDU001034290 |
| AMEX60DDU001006604 | AMEX60DDU001006604 |
| AMEX60DDU001034207 | LOC115462800[nr]\|ATP8B2[hs] |
| AMEX60DDU001036504 | LOC107198385[nr]\|FN3KRP[hs] |
| AMEX60DDU001006386 | AMEX60DDU001006386 |
| AMEX60DDU001019029 | LOC108261387[nr] |
| AMEX60DDU001000002 | AMEX60DDU001000002 |
| AMEX60DDU001021268 | AMEX60DDU001021268 |
| AMEX60DDU001004831 | AMEX60DDU001004831 |
| AMEX60DD012574 | LOC103564084[nr] |
| AMEX60DDU001024478 | AMEX60DDU001024478 |
| AMEX60DDU001015345 | AMEX60DDU001015345 |
| AMEX60DD044572 | LOC107721041[nr]\|TEK[hs] |
| AMEX60DDU001027216 | LOC115481199[nr]\|NAG13[hs] |
| AMEX60DDU001009254 | AMEX60DDU001009254 |
| AMEX60DD049050 | AMEX60DD049050 |
| AMEX60DD016595 | H355_015489[nr]\|SIAH1[hs] |
| AMEX60DD033856 | AMEX60DD033856 |
| AMEX60DD026000 | LOC115097463[nr] |
| AMEX60DD033720 | E1301_TTI003913[nr] |
| AMEX60DDU001032746 | CADR_000019325[nr]\|RHOT1[hs] |
| AMEX60DDU001025804 | AMEX60DDU001025804 |
| AMEX60DDU001015722 | AMEX60DDU001015722 |

| | |
| --- | --- |
| AMEX60DD035583 | AMEX60DD035583 |
| AMEX60DD029990 | NCKAP5L |
| AMEX60DD041090 | AMEX60DD041090 |
| AMEX60DDU001014264 | AMEX60DDU001014264 |
| AMEX60DDU001028966 | AMEX60DDU001028966 |
| AMEX60DDU001002380 | IFI30 |
| AMEX60DD027391 | AMEX60DD027391 |
| AMEX60DDU001028068 | LOC107983321[nr] |
| AMEX60DDU001005381 | AMEX60DDU001005381 |
| AMEX60DD004257 | SPG11 |
| AMEX60DDU001004761 | AMEX60DDU001004761 |
| AMEX60DD036262 | PARP1 |
| AMEX60DDU001027222 | AMEX60DDU001027222 |
| AMEX60DD049517 | PGR |
| AMEX60DD035481 | DR999_PMT08309[nr] |
| AMEX60DD014775 | GABPB2 |
| AMEX60DDU001033713 | LOC115815316[nr] |
| AMEX60DDU001019715 | AMEX60DDU001019715 |
| AMEX60DDU001033183 | AMEX60DDU001033183 |
| AMEX60DDU001031098 | FQN60_006510[nr]\|LOC100130764[hs] |
| AMEX60DD001764 | LOC101943397[nr] |
| AMEX60DD048011 | GCC2 |
| AMEX60DDU001038446 | AMEX60DDU001038446 |
| AMEX60DDU001014023 | AMEX60DDU001014023 |
| AMEX60DD000260 | LOC112120414[nr]\|THADA[hs] |
| AMEX60DD007344 | SSRP1 |
| AMEX60DD047268 | MRPS6 |
| AMEX60DDU001003839 | LOC112543511[nr] |
| AMEX60DDU001017457 | AMEX60DDU001017457 |
| AMEX60DD002197 | AMEX60DD002197 |
| AMEX60DDU001005621 | AMEX60DDU001005621 |
| AMEX60DD009474 | LOC105296308[nr]\|H2AC20[hs] |
| AMEX60DD000245 | AB205_0136590[nr]\|TOP3B[hs] |
| AMEX60DDU001000713 | AMEX60DDU001000713 |
| AMEX60DDU001010163 | SLC22A15 |
| AMEX60DD022704 | GADL1 |
| AMEX60DD025303 | OTUB1 |
| AMEX60DD017620 | GPATCH1 |
| AMEX60DDU001016632 | AMEX60DDU001016632 |
| AMEX60DDU001008366 | AMEX60DDU001008366 |
| AMEX60DD001726 | ATP13A3[nr] |
| AMEX60DDU001023205 | LOC104476559[nr]\|VWA8[hs] |
| AMEX60DD011649 | AMEX60DD011649 |
| AMEX60DD035169 | AMEX60DD035169 |
| AMEX60DDU001002879 | AMEX60DDU001002879 |

| | |
|---|---|
| AMEX60DD039902 | TERF1 |
| AMEX60DD032745 | LOC114595149[nr] |
| AMEX60DDU001029148 | LOC115361035[nr] |
| AMEX60DD029138 | DPX16_21124[nr] |
| AMEX60DDU001031956 | AMEX60DDU001031956 |
| AMEX60DD040690 | LOC112544649[nr] |
| AMEX60DD051542 | HTR6 |
| AMEX60DDU001031838 | AMEX60DDU001031838 |
| AMEX60DDU001036058 | AMEX60DDU001036058 |
| AMEX60DDU001000173 | AMEX60DDU001000173 |
| AMEX60DDU001027688 | AMEX60DDU001027688 |
| AMEX60DD020696 | AMEX60DD020696 |
| AMEX60DD038584 | LOC104049087[nr]\|LOC340186[hs] |
| AMEX60DDU001019952 | AMEX60DDU001019952 |
| AMEX60DD045036 | LRBA[nr] |
| AMEX60DD046147 | SUCLG1 |
| AMEX60DDU001015050 | AMEX60DDU001015050 |
| AMEX60DDU001022089 | IP6K3[nr] |
| AMEX60DD001516 | ECE2 |
| AMEX60DD035674 | SPTBN1 |
| AMEX60DD004987 | GAS2 |
| AMEX60DDU001002851 | AMEX60DDU001002851 |
| AMEX60DDU001019194 | AMEX60DDU001019194 |
| AMEX60DDU001037978 | AMEX60DDU001037978 |
| AMEX60DD020217 | LOC115459995[nr]\|ZNF658[hs] |
| AMEX60DD052655 | AMEX60DD052655 |
| AMEX60DD022611 | D9C73_028124[nr] |
| AMEX60DDU001036808 | DPX16_1217[nr] |
| AMEX60DD005493 | TMEM244 |
| AMEX60DDU001035799 | LOC110171192[nr] |
| AMEX60DD056185 | AMEX60DD056185 |
| AMEX60DD021393 | MYD88 |
| AMEX60DDU001008510 | AMEX60DDU001008510 |
| AMEX60DD005108 | CD44 |
| AMEX60DDU001014904 | AMEX60DDU001014904 |
| AMEX60DDU001025701 | AMEX60DDU001025701 |
| AMEX60DD024383 | LOC115480800[nr]\|COX7A1[hs] |
| AMEX60DDU001010780 | D4764_04G0004990[nr] |
| AMEX60DD015208 | UY3_11531[nr] |
| AMEX60DDU001012256 | AMEX60DDU001012256 |
| AMEX60DD046514 | CCDC142 |
| AMEX60DDU001039237 | AMEX60DDU001039237 |
| AMEX60DD050775 | NDUFA8 |
| AMEX60DD043487 | AMEX60DD043487 |
| AMEX60DD031526 | LOC101951403[nr]\|ZNF436[hs] |

| | |
|---|---|
| AMEX60DDU001013028 | AMEX60DDU001013028 |
| AMEX60DDU001034856 | AMEX60DDU001034856 |
| AMEX60DD041917 | NIPBL |
| AMEX60DD004865 | LOC104517831[nr]\|SYT9[hs] |
| AMEX60DD006096 | ZBTB8OS[nr] |
| AMEX60DDU001011471 | AMEX60DDU001011471 |
| AMEX60DD054971 | LOC109323090[nr]\|CASP8[hs] |
| AMEX60DD044084 | LOC101799506[nr]\|PARM1[hs] |
| AMEX60DD028899 | FNIP1 |
| AMEX60DD022238 | AMEX60DD022238 |
| AMEX60DDU001028152 | AMEX60DDU001028152 |
| AMEX60DD028933 | AMEX60DD028933 |
| AMEX60DD054457 | DTX2 |
| AMEX60DD030749 | AMEX60DD030749 |
| AMEX60DD044684 | TIFA |
| AMEX60DDU001037110 | AMEX60DDU001037110 |
| AMEX60DD048883 | AMEX60DD048883 |
| AMEX60DD004039 | LACTB |
| AMEX60DDU001026708 | LOC108785065[nr] |
| AMEX60DDU001023770 | LOC108704594[nr] |
| AMEX60DDU001021186 | LOC115407143[nr] |
| AMEX60DD001810 | SMC4 |
| AMEX60DD040944 | LOC114789697[nr] |
| AMEX60DD045375 | TRAPPC11 |
| AMEX60DD018285 | SUCO |
| AMEX60DD054345 | LOC108698892[nr]\|NYNRIN[hs] |
| AMEX60DD036724 | LOC100619290[nr]\|ZNF84[hs] |
| AMEX60DDU001028707 | LOC106531777[nr] |
| AMEX60DD031988 | ACP5 |
| AMEX60DDU001022926 | AMEX60DDU001022926 |
| AMEX60DD016274 | TBC1D17 |
| AMEX60DDU001037683 | AMEX60DDU001037683 |
| AMEX60DDU001006750 | AMEX60DDU001006750 |
| AMEX60DDU001042128 | AMEX60DDU001042128 |
| AMEX60DD007535 | LOC101560988[nr]\|RPS3[hs] |
| AMEX60DDU001001816 | AMEX60DDU001001816 |
| AMEX60DDU001016781 | LOC106543051[nr] |
| AMEX60DD028953 | DDX46 |
| AMEX60DD046310 | ORF2[nr] |
| AMEX60DDU001012573 | LOC116219103[nr] |
| AMEX60DD030102 | FAT2 |
| AMEX60DD030855 | AMEX60DD030855 |
| AMEX60DDU001035293 | AMEX60DDU001035293 |
| AMEX60DDU001020411 | LOC112844208[nr] |
| AMEX60DDU001018767 | AMEX60DDU001018767 |

| | |
|---|---|
| AMEX60DD023072 | AMEX60DD023072 |
| AMEX60DD003886 | REC114 |
| AMEX60DD031202 | AMEX60DD031202 |
| AMEX60DD004586 | FTH1[hs] |
| AMEX60DD045245 | ROHU_009640[nr]\|CBR4[hs] |
| AMEX60DD047745 | UBE3A |
| AMEX60DD013337 | LOC102346768[nr] |
| AMEX60DD036034 | LOC113049919[nr] |
| AMEX60DDU001018548 | LOC107983669[nr] |
| AMEX60DDU001009804 | AMEX60DDU001009804 |
| AMEX60DD048028 | AMEX60DD048028 |
| AMEX60DDU001003348 | AMEX60DDU001003348 |
| AMEX60DDU001032570 | AMEX60DDU001032570 |
| AMEX60DD042982 | SECISBP2 |
| AMEX60DD004031 | AMEX60DD004031 |
| AMEX60DDU001006024 | AMEX60DDU001006024 |
| AMEX60DDU001036343 | AMEX60DDU001036343 |
| AMEX60DDU001036148 | AMEX60DDU001036148 |
| AMEX60DD025859 | EIF2AK1 |
| AMEX60DD014363 | LOC114645452[nr] |
| AMEX60DD030955 | LOC114645452[nr] |
| AMEX60DD032880 | LOC114645452[nr] |
| AMEX60DDU001001868 | AMEX60DDU001001868 |
| AMEX60DD035367 | USP34 |
| AMEX60DD029986 | ADCY6 |
| AMEX60DD038261 | PAK1IP1 |
| AMEX60DDU001025327 | AMEX60DDU001025327 |
| AMEX60DD010629 | CSNK2B |
| AMEX60DD024816 | GEMIN7 |
| AMEX60DD034675 | PARG[nr] |
| AMEX60DD024307 | AMEX60DD024307 |
| AMEX60DDU001041770 | AMEX60DDU001041770 |
| AMEX60DD000027 | LOC115074266[nr] |
| AMEX60DD053289 | BTBD16 |
| AMEX60DDU001013194 | AMEX60DDU001013194 |
| AMEX60DDU001003403 | AMEX60DDU001003403 |
| AMEX60DDU001015371 | AMEX60DDU001015371 |
| AMEX60DD030117 | GPX3 |
| AMEX60DD038242 | SPATA48[nr] |
| AMEX60DDU001018800 | AMEX60DDU001018800 |
| AMEX60DDU001003630 | TTC12 |
| AMEX60DD006424 | PPFIBP1 |
| AMEX60DD024174 | HYAL3[nr]\|HYAL2[hs] |
| AMEX60DD035682 | CCDC88A |
| AMEX60DD027222 | DNMT3B |

| | |
|---|---|
| AMEX60DDU001018188 | LOC115084588[nr] |
| AMEX60DD047285 | GARS-AIRS-GART[nr]\|GART[hs] |
| AMEX60DD018736 | AMEX60DD018736 |
| AMEX60DD042748 | STARD4[nr] |
| AMEX60DD017557 | AMEX60DD017557 |
| AMEX60DD009448 | GSONMT00040290001[nr]\|RAB2B[hs] |
| AMEX60DD031517 | AMEX60DD031517 |
| AMEX60DDU001021598 | AMEX60DDU001021598 |
| AMEX60DDU001009688 | AMEX60DDU001009688 |
| AMEX60DDU001012795 | AMEX60DDU001012795 |
| AMEX60DDU001026672 | AMEX60DDU001026672 |
| AMEX60DDU001017075 | AMEX60DDU001017075 |
| AMEX60DD039198 | AMEX60DD039198 |
| AMEX60DDU001037802 | AMEX60DDU001037802 |
| AMEX60DD044215 | AMEX60DD044215 |
| AMEX60DDU001031301 | AMEX60DDU001031301 |
| AMEX60DD024086 | ACY1 |
| AMEX60DD027963 | RUSF1 |
| AMEX60DD035526 | AMEX60DD035526 |
| AMEX60DDU001012468 | AMEX60DDU001012468 |
| AMEX60DDU001021117 | AMEX60DDU001021117 |
| AMEX60DD002500 | AMEX60DD002500 |
| AMEX60DD043308 | VPS13A |
| AMEX60DDU001029461 | AMEX60DDU001029461 |
| AMEX60DD049775 | RELT |
| AMEX60DD054859 | PROCA1[nr]\|PLA2G3[hs] |
| AMEX60DDU001002842 | FD755_019921[nr]\|LOC340211[hs] |
| AMEX60DDU001017550 | AMEX60DDU001017550 |
| AMEX60DD014588 | PARPI_0015651[nr] |
| AMEX60DD002161 | LOC113114959[nr]\|RHBDD1[hs] |
| AMEX60DD051392 | LRRC47 |
| AMEX60DD014930 | AMEX60DD014930 |
| AMEX60DDU001005825 | LOC115370421[nr] |
| AMEX60DD026823 | ENO2[nr] |
| AMEX60DDU001013945 | LOC112844208[nr] |
| AMEX60DDU001014711 | LOC112844208[nr] |
| AMEX60DD034794 | PHACTR2 |
| AMEX60DDU001019536 | AMEX60DDU001019536 |
| AMEX60DDU001017746 | AMEX60DDU001017746 |
| AMEX60DDU001014536 | AMEX60DDU001014536 |
| AMEX60DDU001040883 | AMEX60DDU001040883 |
| AMEX60DD026302 | AMEX60DD026302 |
| AMEX60DDU001005864 | LOC103808192[nr]\|CCDC88A[hs] |
| AMEX60DDU001025993 | AMEX60DDU001025993 |
| AMEX60DD003158 | AMEX60DD003158 |

| | |
|---|---|
| AMEX60DD055011 | LOC115474674[nr]\|CYP20A1[hs] |
| AMEX60DDU001004220 | AMEX60DDU001004220 |
| AMEX60DDU001012817 | AMEX60DDU001012817 |
| AMEX60DDU001018691 | AMEX60DDU001018691 |
| AMEX60DDU001010012 | AMEX60DDU001010012 |
| AMEX60DD016360 | RPS11 |
| AMEX60DD010640 | EOD39_5258[nr] |
| AMEX60DDU001031286 | AMEX60DDU001031286 |
| AMEX60DD003809 | TSPAN3 |
| AMEX60DD014809 | AMEX60DD014809 |
| AMEX60DDU001033360 | AMEX60DDU001033360 |
| AMEX60DDU001016911 | LOC107982816[nr]\|LOC105373926[hs] |
| AMEX60DDU001012451 | PARPI_0016601[nr] |
| AMEX60DD030635 | HS3ST3B1[nr] |
| AMEX60DDU001021001 | AMEX60DDU001021001 |
| AMEX60DDU001030004 | AMEX60DDU001030004 |
| AMEX60DD006194 | ZNF397[nr]\|ZNF84[hs] |
| AMEX60DD001659 | LOC113983590[nr] |
| AMEX60DD054885 | AMEX60DD054885 |
| AMEX60DDU001031859 | LOC115084588[nr] |
| AMEX60DDU001011676 | LOC109070583[nr]\|HARBI1[hs] |
| AMEX60DD046587 | LOC107106186[nr]\|ZNF268[hs] |
| AMEX60DDU001026087 | AMEX60DDU001026087 |
| AMEX60DDU001036286 | AMEX60DDU001036286 |
| AMEX60DDU001018038 | AMEX60DDU001018038 |
| AMEX60DD018209 | AMEX60DD018209 |
| AMEX60DD045937 | SORCS2 |
| AMEX60DD002665 | GPC1 |
| AMEX60DDU001002546 | AMEX60DDU001002546 |
| AMEX60DDU001019009 | LOC107575093[nr] |
| AMEX60DDU001003338 | AMEX60DDU001003338 |
| AMEX60DD006877 | AMEX60DD006877 |
| AMEX60DDU001004039 | UY3_00081[nr] |
| AMEX60DDU001020548 | AMEX60DDU001020548 |
| AMEX60DDU001029011 | AMEX60DDU001029011 |
| AMEX60DD021865 | PDSS1 |
| AMEX60DDU001021771 | AMEX60DDU001021771 |
| AMEX60DD038996 | CLPTM1L[hs] |
| AMEX60DDU001019805 | AMEX60DDU001019805 |
| AMEX60DD017992 | AMEX60DD017992 |
| AMEX60DDU001001744 | LOC106703295[nr] |
| AMEX60DD055740 | AMEX60DD055740 |
| AMEX60DD012225 | AMEX60DD012225 |
| AMEX60DDU001042148 | AMEX60DDU001042148 |
| AMEX60DD019309 | GNG12 |

| | |
|---|---|
| AMEX60DD008094 | AMEX60DD008094 |
| AMEX60DDU001006507 | AMEX60DDU001006507 |
| AMEX60DD025231 | CCDC85B |
| AMEX60DDU001012418 | AMEX60DDU001012418 |
| AMEX60DD020878 | ZDHHC4 |
| AMEX60DDU001007367 | LOC111190745[nr] |
| AMEX60DDU001012915 | AMEX60DDU001012915 |
| AMEX60DDU001035064 | AMEX60DDU001035064 |
| AMEX60DD020804 | RPL3L[nr]\|RPL3[hs] |
| AMEX60DDU001030655 | AMEX60DDU001030655 |
| AMEX60DDU001039562 | DHX36.S[nr] |
| AMEX60DDU001040674 | AMEX60DDU001040674 |
| AMEX60DD009774 | MYO1D |
| AMEX60DDU001030323 | LOC100130764[hs] |
| AMEX60DD042055 | PARP8 |
| AMEX60DDU001013354 | LOC108698892[nr]\|NYNRIN[hs] |
| AMEX60DD045450 | ASAH1 |
| AMEX60DDU001034402 | DPX16_2238[nr] |
| AMEX60DD004497 | LOC115469674[nr]\|MUC5B[hs] |
| AMEX60DD037912 | DUI87_18584[nr]\|FBXL2[hs] |
| AMEX60DD043257 | AMEX60DD043257 |
| AMEX60DDU001036571 | AMEX60DDU001036571 |
| AMEX60DDU001006933 | AAES_30040[nr]\|BIN3[hs] |
| AMEX60DD043534 | IGFBP7 |
| AMEX60DDU001027373 | AMEX60DDU001027373 |
| AMEX60DDU001021476 | AMEX60DDU001021476 |
| AMEX60DD028208 | PROD1[nr] |
| AMEX60DDU001002800 | LOC106732794[nr] |
| AMEX60DD017706 | AMEX60DD017706 |
| AMEX60DD024308 | NCCRP1[hs] |
| AMEX60DD003079 | EIF4E2 |
| AMEX60DD039415 | SPIRE1 |
| AMEX60DD018525 | UAP1 |
| AMEX60DDU001016678 | LOC115478996[nr] |
| AMEX60DD024868 | LOC103306367[nr]\|LOC107984745[hs] |
| AMEX60DDU001038681 | E1301_TTI015688[nr] |
| AMEX60DD031613 | LOC114468213[nr]\|PET100[hs] |
| AMEX60DDU001021134 | LOC102461666[nr] |
| AMEX60DDU001003874 | MRPS16 |
| AMEX60DD050962 | FLJ31318[hs] |
| AMEX60DDU001014733 | AMEX60DDU001014733 |
| AMEX60DDU001016128 | AMEX60DDU001016128 |
| AMEX60DDU001005171 | AMEX60DDU001005171 |
| AMEX60DD047784 | LOC115470596[nr]\|PPP2R3B[hs] |
| AMEX60DDU001024269 | D9C73_028124[nr] |

| | |
|---|---|
| AMEX60DD045810 | LAP3 |
| AMEX60DD004553 | AMEX60DD004553 |
| AMEX60DD016674 | VSTM2B |
| AMEX60DDU001004846 | AMEX60DDU001004846 |
| AMEX60DD050665 | AMEX60DD050665 |
| AMEX60DDU001008802 | ASZ78_001595[nr]\|ANAPC13[hs] |
| AMEX60DD051095 | KIAA2013 |
| AMEX60DD012969 | POP7 |
| AMEX60DD009167 | LOC115481726[nr]\|PPHLN1[hs] |
| AMEX60DD011814 | L2HGDH |
| AMEX60DD051567 | PARPI_0009440[nr] |
| AMEX60DD029299 | AMEX60DD029299 |
| AMEX60DDU001009870 | LOC100491442[nr] |
| AMEX60DDU001023872 | LOC110958337[nr]\|CUBN[hs] |
| AMEX60DDU001033871 | AMEX60DDU001033871 |
| AMEX60DDU001013560 | AMEX60DDU001013560 |
| AMEX60DDU001033604 | LOC115096381[nr] |
| AMEX60DDU001013228 | AMEX60DDU001013228 |
| AMEX60DD000918 | AMEX60DD000918 |
| AMEX60DDU001016191 | AMEX60DDU001016191 |
| AMEX60DDU001022313 | LOC107982642[nr] |
| AMEX60DD049452 | TLCD4.S[nr]\|TLCD4[hs] |
| AMEX60DDU001000818 | AMEX60DDU001000818 |
| AMEX60DD047873 | COL4A1 |
| AMEX60DDU001008174 | AMEX60DDU001008174 |
| AMEX60DDU001035907 | AMEX60DDU001035907 |
| AMEX60DD014987 | LOC108699649[nr] |
| AMEX60DDU001010637 | AMEX60DDU001010637 |
| AMEX60DD004350 | LOC115079357[nr]\|SLC9C2[hs] |
| AMEX60DD018666 | QSOX1 |
| AMEX60DD021844 | LOC103581768[nr]\|MPP7[hs] |
| AMEX60DDU001009587 | AMEX60DDU001009587 |
| AMEX60DD039872 | LOC115130018[nr] |
| AMEX60DD031519 | SLC16A3 |
| AMEX60DDU001001042 | CFAP161[nr] |
| AMEX60DDU001016591 | AMEX60DDU001016591 |
| AMEX60DDU001023248 | LOC112547415[nr] |
| AMEX60DD004092 | MINDY2 |
| AMEX60DDU001039924 | LOC112545658[nr] |
| AMEX60DD032228 | LOC114789697[nr] |
| AMEX60DDU001035423 | AMEX60DDU001035423 |
| AMEX60DD048990 | AMEX60DD048990 |
| AMEX60DDU001018474 | LOC109200410[nr]\|LOC105373926[hs] |
| AMEX60DD047073 | AMEX60DD047073 |
| AMEX60DDU001019723 | AMEX60DDU001019723 |

| | |
|---|---|
| AMEX60DD053577 | TMEM45B.L[nr]\|TMEM45B[hs] |
| AMEX60DD025220 | ATL3 |
| AMEX60DDU001018202 | AMEX60DDU001018202 |
| AMEX60DD051852 | CHCHD1.L[nr]\|CHCHD1[hs] |
| AMEX60DD010795 | LOC115466141[nr]\|RPL5[hs] |
| AMEX60DD037976 | LOC112547415[nr] |
| AMEX60DD009919 | G6PC3 |
| AMEX60DDU001019139 | AMEX60DDU001019139 |
| AMEX60DD004954 | LOC108796330[nr]\|CCDC34[hs] |
| AMEX60DDU001030806 | AMEX60DDU001030806 |
| AMEX60DDU001034304 | LOC106098505[nr] |
| AMEX60DD044993 | AMEX60DD044993 |
| AMEX60DD038990 | RBFA[nr] |
| AMEX60DD011242 | AMEX60DD011242 |
| AMEX60DDU001017313 | AMEX60DDU001017313 |
| AMEX60DD011500 | GCHFR[hs] |
| AMEX60DD037464 | MAP7D3 |
| AMEX60DDU001017832 | AMEX60DDU001017832 |
| AMEX60DD024349 | LRFN1 |
| AMEX60DDU001037286 | AMEX60DDU001037286 |
| AMEX60DD025265 | PPP2R5B |
| AMEX60DDU001038891 | AMEX60DDU001038891 |
| AMEX60DD033263 | KLF11 |
| AMEX60DDU001002157 | AMEX60DDU001002157 |
| AMEX60DDU001014792 | AMEX60DDU001014792 |
| AMEX60DD009494 | AMEX60DD009494 |
| AMEX60DDU001035331 | AMEX60DDU001035331 |
| AMEX60DDU001031875 | AMEX60DDU001031875 |
| AMEX60DDU001032456 | AMEX60DDU001032456 |
| AMEX60DDU001033683 | AMEX60DDU001033683 |
| AMEX60DD039712 | TCEA1 |
| AMEX60DD042959 | AUH[nr] |
| AMEX60DDU001025486 | AMEX60DDU001025486 |
| AMEX60DDU001006359 | LOC115533525[nr]\|HARBI1[hs] |
| AMEX60DDU001034432 | ROHU_010238[nr] |
| AMEX60DDU001024709 | LOC112546540[nr] |
| AMEX60DDU001014166 | CDO1[nr] |
| AMEX60DD054846 | LOC115096738[nr]\|TLCD1[hs] |
| AMEX60DDU001019129 | AMEX60DDU001019129 |
| AMEX60DD026499 | AMEX60DD026499 |
| AMEX60DD002521 | BRF2 |
| AMEX60DD027824 | AMEX60DD027824 |
| AMEX60DD050217 | LOC114595149[nr] |
| AMEX60DD002064 | LOC104641120[nr]\|SLC9A9[hs] |
| AMEX60DDU001019238 | LOC115384260[nr] |

| | |
|---|---|
| AMEX60DDU001014655 | LOC108697507[nr] |
| AMEX60DDU001033634 | AMEX60DDU001033634 |
| AMEX60DD046899 | CFAP44.L[nr]\|CFAP44[hs] |
| AMEX60DDU001040241 | AMEX60DDU001040241 |
| AMEX60DDU001030919 | AMEX60DDU001030919 |
| AMEX60DDU001039524 | AMEX60DDU001039524 |
| AMEX60DD044323 | GPRIN3 |
| AMEX60DDU001023178 | AMEX60DDU001023178 |
| AMEX60DD010868 | AMEX60DD010868 |
| AMEX60DD052665 | LOC103592445[nr] |
| AMEX60DD008817 | FGD2 |
| AMEX60DD008069 | LOC114595149[nr] |
| AMEX60DDU001033687 | AMEX60DDU001033687 |
| AMEX60DD053358 | AMEX60DD053358 |
| AMEX60DDU001010285 | C1GALT1C1 |
| AMEX60DDU001040772 | AMEX60DDU001040772 |
| AMEX60DDU001035981 | AMEX60DDU001035981 |
| AMEX60DDU001011793 | LOC113409400[nr] |
| AMEX60DD043205 | AMEX60DD043205 |
| AMEX60DD022070 | LOC115572840[nr] |
| AMEX60DDU001025864 | AMEX60DDU001025864 |
| AMEX60DD012636 | AMEX60DD012636 |
| AMEX60DD051572 | PHF13.S[nr]\|PHF13[hs] |
| AMEX60DDU001024988 | AMEX60DDU001024988 |
| AMEX60DD003523 | ASB7 |
| AMEX60DD028634 | MYL9 |
| AMEX60DDU001028251 | AMEX60DDU001028251 |
| AMEX60DDU001010098 | LOC111922776[nr] |
| AMEX60DDU001041877 | AMEX60DDU001041877 |
| AMEX60DDU001009403 | AMEX60DDU001009403 |
| AMEX60DDU001036221 | LOC114865611[nr]\|ERV3-2[hs] |
| AMEX60DDU001037705 | AMEX60DDU001037705 |
| AMEX60DD049233 | AMEX60DD049233 |
| AMEX60DD017471 | AMEX60DD017471 |
| AMEX60DDU001016680 | AMEX60DDU001016680 |
| AMEX60DDU001009409 | AMEX60DDU001009409 |
| AMEX60DDU001019990 | AMEX60DDU001019990 |
| AMEX60DD038442 | LOC115085128[nr]\|MRS2[hs] |
| AMEX60DDU001025115 | AMEX60DDU001025115 |
| AMEX60DDU001009125 | FUT11 |
| AMEX60DD016398 | LOC115466453[nr]\|CLEC4M[hs] |
| AMEX60DD007447 | AMEX60DD007447 |
| AMEX60DD011495 | STYX |
| AMEX60DDU001022957 | AMEX60DDU001022957 |
| AMEX60DD027973 | AMEX60DD027973 |

| | |
| --- | --- |
| AMEX60DDU001010111 | LOC568735[nr]\|NAG13[hs] |
| AMEX60DD041010 | AMEX60DD041010 |
| AMEX60DDU001041345 | LOC116043362[nr] |
| AMEX60DDU001001607 | TAF1C |
| AMEX60DDU001008525 | VMD2[nr] |
| AMEX60DDU001000885 | AMEX60DDU001000885 |
| AMEX60DD024584 | AKT2 |
| AMEX60DD027968 | SRCAP |
| AMEX60DDU001000588 | IP6K3[nr] |
| AMEX60DD000557 | AMEX60DD000557 |
| AMEX60DDU001039907 | AMEX60DDU001039907 |
| AMEX60DD032219 | ZNF180[nr]\|ZNF84[hs] |
| AMEX60DD031523 | CSNK1D |
| AMEX60DDU001001927 | AMEX60DDU001001927 |
| AMEX60DDU001033599 | FTH1[hs] |
| AMEX60DDU001022146 | LOC115088534[nr]\|HARBI1[hs] |
| AMEX60DD010367 | RACK1 |
| AMEX60DDU001034848 | D9C73_028119[nr] |
| AMEX60DDU001024128 | AMEX60DDU001024128 |
| AMEX60DDU001009904 | AMEX60DDU001009904 |
| AMEX60DD044877 | STX17 |
| AMEX60DDU001030710 | AMEX60DDU001030710 |
| AMEX60DD050829 | RPL21 |
| AMEX60DDU001015143 | AMEX60DDU001015143 |
| AMEX60DD016302 | AMEX60DD016302 |
| AMEX60DDU001033821 | AMEX60DDU001033821 |
| AMEX60DDU001020698 | LOC114595149[nr] |
| AMEX60DD033711 | TPBG |
| AMEX60DD017398 | ZSWIM9[nr] |
| AMEX60DD017583 | LOC115466447[nr]\|ZNF846[hs] |
| AMEX60DD054975 | STRADB |
| AMEX60DD056073 | LOC104164281[nr]\|HEG1[hs] |
| AMEX60DDU001020192 | LOC101944505[nr] |
| AMEX60DD004509 | IFITM10 |
| AMEX60DDU001028679 | AMEX60DDU001028679 |
| AMEX60DD007509 | LOC114595149[nr] |
| AMEX60DDU001035057 | AMEX60DDU001035057 |
| AMEX60DDU001010457 | AMEX60DDU001010457 |
| AMEX60DDU001003027 | AMEX60DDU001003027 |
| AMEX60DDU001023702 | AMEX60DDU001023702 |
| AMEX60DDU001001245 | AMEX60DDU001001245 |
| AMEX60DDU001022010 | LOC106527161[nr] |
| AMEX60DD038026 | BBS9 |
| AMEX60DDU001034448 | AMEX60DDU001034448 |
| AMEX60DDU001002831 | PARPI_0027357[nr] |

| | |
|---|---|
| AMEX60DDU001036057 | AMEX60DDU001036057 |
| AMEX60DD037215 | AMEX60DD037215 |
| AMEX60DDU001018562 | AMEX60DDU001018562 |
| AMEX60DD004581 | BET1L |
| AMEX60DD018669 | AMEX60DD018669 |
| AMEX60DD012549 | SPEN[nr] |
| AMEX60DD017178 | ZCCHC14 |
| AMEX60DD006217 | OPTN |
| AMEX60DD053277 | WDR11 |
| AMEX60DDU001012728 | LOC115088534[nr]\|HARBI1[hs] |
| AMEX60DD054439 | LOC106573759[nr] |
| AMEX60DD023878 | LRIG1 |
| AMEX60DDU001020001 | AMEX60DDU001020001 |
| AMEX60DDU001003761 | LOC115083494[nr]\|HARBI1[hs] |
| AMEX60DD033022 | AMEX60DD033022 |
| AMEX60DD021619 | AMEX60DD021619 |
| AMEX60DD003420 | DPP8 |
| AMEX60DD008863 | LOC113036701[nr]\|PEG10[hs] |
| AMEX60DD029860 | BAZ2A |
| AMEX60DDU001009755 | AMEX60DDU001009755 |
| AMEX60DD039760 | AMEX60DD039760 |
| AMEX60DDU001002882 | AMEX60DDU001002882 |
| AMEX60DD008334 | AMEX60DD008334 |
| AMEX60DDU001009771 | AMEX60DDU001009771 |
| AMEX60DDU001002826 | LOC104949780[nr] |
| AMEX60DDU001020596 | LOC114595149[nr] |
| AMEX60DD050461 | SURF6 |
| AMEX60DD017662 | SS18L2 |
| AMEX60DDU001023288 | AMEX60DDU001023288 |
| AMEX60DDU001003891 | AMEX60DDU001003891 |
| AMEX60DD021618 | RBM33 |
| AMEX60DD034316 | LOC115481199[nr]\|PEG10[hs] |
| AMEX60DD027853 | AMEX60DD027853 |
| AMEX60DD022202 | CDK14 |
| AMEX60DDU001018062 | AMEX60DDU001018062 |
| AMEX60DDU001014232 | AMEX60DDU001014232 |
| AMEX60DDU001025102 | AMEX60DDU001025102 |
| AMEX60DDU001009399 | E1301_TTI015688[nr]\|NPM1[hs] |
| AMEX60DD016896 | LOC108799222[nr] |
| AMEX60DDU001012717 | LOC112547415[nr]\|ZKSCAN7[hs] |
| AMEX60DD018259 | AMEX60DD018259 |
| AMEX60DD022842 | ZNF185 |
| AMEX60DDU001035609 | AMEX60DDU001035609 |
| AMEX60DDU001029858 | AMEX60DDU001029858 |
| AMEX60DDU001017752 | AMEX60DDU001017752 |

| | |
|---|---|
| AMEX60DDU001017966 | LOC103281815[nr] |
| AMEX60DDU001010974 | AMEX60DDU001010974 |
| AMEX60DD040050 | DECR1 |
| AMEX60DDU001028254 | AMEX60DDU001028254 |
| AMEX60DDU001012645 | AMEX60DDU001012645 |
| AMEX60DDU001004237 | AMEX60DDU001004237 |
| AMEX60DD039120 | ZBTB14 |
| AMEX60DDU001034418 | LOC112435902[nr] |
| AMEX60DDU001006810 | AMEX60DDU001006810 |
| AMEX60DD023307 | AMEX60DD023307 |
| AMEX60DDU001026115 | AMEX60DDU001026115 |
| AMEX60DD050982 | LOC109925635[nr]\|FKBP15[hs] |
| AMEX60DDU001013804 | AMEX60DDU001013804 |
| AMEX60DDU001003428 | PARPI_0014898[nr] |
| AMEX60DDU001008452 | LOC102456011[nr] |
| AMEX60DDU001029025 | AMEX60DDU001029025 |
| AMEX60DDU001005010 | AMEX60DDU001005010 |
| AMEX60DDU001036202 | AMEX60DDU001036202 |
| AMEX60DD021843 | LOC108718775[nr]\|MPP7[hs] |
| AMEX60DD018108 | AMEX60DD018108 |
| AMEX60DD018485 | AMEX60DD018485 |
| AMEX60DD023782 | AMEX60DD023782 |
| AMEX60DD027033 | AMEX60DD027033 |
| AMEX60DDU001032340 | AMEX60DDU001032340 |
| AMEX60DD042405 | AMEX60DD042405 |
| AMEX60DDU001007071 | AMEX60DDU001007071 |
| AMEX60DD028525 | LOC115475658[nr]\|ASAP1[hs] |
| AMEX60DDU001034874 | AMEX60DDU001034874 |
| AMEX60DD025885 | BRI3 |
| AMEX60DDU001023552 | LOC102461666[nr] |
| AMEX60DDU001038727 | AMEX60DDU001038727 |
| AMEX60DDU001030753 | AMEX60DDU001030753 |
| AMEX60DDU001037236 | VMD2[nr] |
| AMEX60DD003970 | LOC112547415[nr] |
| AMEX60DDU001005526 | AMEX60DDU001005526 |
| AMEX60DDU001019727 | AMEX60DDU001019727 |
| AMEX60DD006379 | PHTF2 |
| AMEX60DDU001009463 | CAMK1D |
| AMEX60DD001730 | LOC115099438[nr]\|LRRC15[hs] |
| AMEX60DD020781 | CIAO3 |
| AMEX60DDU001026013 | VMD2[nr] |
| AMEX60DDU001031639 | AMEX60DDU001031639 |
| AMEX60DD005837 | LOC115073455[nr] |
| AMEX60DD037873 | LOC108431284[nr]\|SIAH2[hs] |
| AMEX60DD013369 | AMEX60DD013369 |

| | |
| --- | --- |
| AMEX60DD028434 | SAMHD1[hs] |
| AMEX60DD031964 | AMEX60DD031964 |
| AMEX60DDU001003425 | AMEX60DDU001003425 |
| AMEX60DD015220 | LOC104026143[nr]\|SSR2[hs] |
| AMEX60DD009772 | CDK5R1 |
| AMEX60DD034424 | ANAPC1 |
| AMEX60DD034171 | AMEX60DD034171 |
| AMEX60DD050849 | LOC114073290[nr] |
| AMEX60DD024815 | CYP2F1[hs] |
| AMEX60DD005919 | LOC102374510[nr] |
| AMEX60DD042268 | AMEX60DD042268 |
| AMEX60DDU001033232 | AMEX60DDU001033232 |
| AMEX60DD043045 | FAM210A |
| AMEX60DD029889 | DNAJC14 |
| AMEX60DDU001019332 | AMEX60DDU001019332 |
| AMEX60DD017436 | TNNT1 |
| AMEX60DDU001032032 | LOC112543511[nr] |
| AMEX60DD043462 | AMEX60DD043462 |
| AMEX60DD017461 | EGK_13047[nr]\|CMIP[hs] |
| AMEX60DD021041 | AMEX60DD021041 |
| AMEX60DD009921 | TMEM101 |
| AMEX60DDU001023356 | VMD2[nr] |
| AMEX60DDU001034670 | XELAEV_18045817MG[nr] |
| AMEX60DDU001001870 | LOC102461666[nr] |
| AMEX60DDU001033272 | AMEX60DDU001033272 |
| AMEX60DD008499 | AMEX60DD008499 |
| AMEX60DD055698 | OLA1 |
| AMEX60DD042606 | AMEX60DD042606 |
| AMEX60DDU001040122 | AMEX60DDU001040122 |
| AMEX60DDU001005504 | AMEX60DDU001005504 |
| AMEX60DD000556 | AMEX60DD000556 |
| AMEX60DDU001016172 | AMEX60DDU001016172 |
| AMEX60DD050809 | ASTN2 |
| AMEX60DDU001008354 | AMEX60DDU001008354 |
| AMEX60DDU001017701 | AMEX60DDU001017701 |
| AMEX60DD017322 | LOC113937894[nr]\|RPL32[hs] |
| AMEX60DDU001012773 | XELAEV_18043786MG[nr] |
| AMEX60DDU001017556 | LOC106702273[nr] |
| AMEX60DD021559 | AMEX60DD021559 |
| AMEX60DD042804 | AP3S1[hs] |
| AMEX60DDU001027427 | LOC108710362[nr] |
| AMEX60DD045283 | LOC103174533[nr] |
| AMEX60DD036903 | LOC115094319[nr]\|STARD10[hs] |
| AMEX60DDU001027384 | AMEX60DDU001027384 |
| AMEX60DDU001018343 | AMEX60DDU001018343 |

| | |
|---|---|
| AMEX60DDU001037816 | AMEX60DDU001037816 |
| AMEX60DD004804 | LYVE1 |
| AMEX60DD046516 | AMEX60DD046516 |
| AMEX60DD037970 | TRANK1 |
| AMEX60DD011421 | CLMN |
| AMEX60DD007159 | LOC115074684[nr] |
| AMEX60DDU001037487 | AMEX60DDU001037487 |
| AMEX60DDU001005832 | UY3_00202[nr]\|KIAA1702[hs] |
| AMEX60DDU001035045 | DPX16_2238[nr] |
| AMEX60DDU001034337 | LOC101938736[nr] |
| AMEX60DD002314 | AMOTL2 |
| AMEX60DD032064 | IER2 |
| AMEX60DD040402 | AMEX60DD040402 |
| AMEX60DDU001041445 | AMEX60DDU001041445 |
| AMEX60DDU001007283 | AMEX60DDU001007283 |
| AMEX60DDU001038690 | AMEX60DDU001038690 |
| AMEX60DDU001020557 | LOC107987042[hs] |
| AMEX60DD056744 | LOC114789635[nr]\|ZNF420[hs] |
| AMEX60DD002412 | AMEX60DD002412 |
| AMEX60DD040225 | YWHAZ[nr] |
| AMEX60DDU001037780 | LOC107721237[nr] |
| AMEX60DD023073 | PRDM9 |
| AMEX60DDU001020207 | AMEX60DDU001020207 |
| AMEX60DDU001019827 | AMEX60DDU001019827 |
| AMEX60DDU001001338 | AMEX60DDU001001338 |
| AMEX60DDU001001100 | AMEX60DDU001001100 |
| AMEX60DD013216 | LOC115078748[nr]\|ST6GAL2[hs] |
| AMEX60DDU001039527 | AMEX60DDU001039527 |
| AMEX60DDU001031528 | AMEX60DDU001031528 |
| AMEX60DDU001013692 | AMEX60DDU001013692 |
| AMEX60DDU001019163 | AMEX60DDU001019163 |
| AMEX60DD049024 | MED4 |
| AMEX60DD051530 | MUL1 |
| AMEX60DDU001001363 | UVRAG |
| AMEX60DDU001011613 | TP53I3 |
| AMEX60DDU001004028 | LOC112843873[nr] |
| AMEX60DDU001023203 | AMEX60DDU001023203 |
| AMEX60DD015163 | AMEX60DD015163 |
| AMEX60DDU001020236 | AMEX60DDU001020236 |
| AMEX60DD054175 | PARPI_0006348[nr] |
| AMEX60DD028232 | RNF112 |
| AMEX60DDU001012048 | AB205_0126880[nr]\|COPG1[hs] |
| AMEX60DDU001001757 | AMEX60DDU001001757 |
| AMEX60DDU001012588 | AMEX60DDU001012588 |
| AMEX60DDU001018212 | AMEX60DDU001018212 |

| | |
|---|---|
| AMEX60DD050708 | AMEX60DD050708 |
| AMEX60DD049599 | AMEX60DD049599 |
| AMEX60DDU001005292 | AMEX60DDU001005292 |
| AMEX60DD021043 | HDAC6 |
| AMEX60DD056722 | LOC102932778[nr]\|ZNF850[hs] |
| AMEX60DDU001033348 | AMEX60DDU001033348 |
| AMEX60DDU001002547 | AMEX60DDU001002547 |
| AMEX60DD053705 | AMEX60DD053705 |
| AMEX60DD051802 | ARL6 |
| AMEX60DD020432 | DR999_PMT13423[nr]\|METRN[hs] |
| AMEX60DDU001002761 | AMEX60DDU001002761 |
| AMEX60DD025601 | NUDT16[nr] |
| AMEX60DDU001015354 | AMEX60DDU001015354 |
| AMEX60DD018676 | LOC115099793[nr] |
| AMEX60DDU001008338 | XELAEV_18005457MG[nr] |
| AMEX60DDU001009149 | SEC24C |
| AMEX60DDU001030780 | AMEX60DDU001030780 |
| AMEX60DD017192 | EOD39_14575[nr] |
| AMEX60DD033354 | MYT1L |
| AMEX60DD051199 | AMEX60DD051199 |
| AMEX60DD035616 | AMEX60DD035616 |
| AMEX60DD031385 | AMEX60DD031385 |
| AMEX60DD008020 | AHCYL2 |
| AMEX60DD056090 | AMEX60DD056090 |
| AMEX60DD030760 | AMEX60DD030760 |
| AMEX60DDU001012955 | MDA_GLEAN10006427[nr] |
| AMEX60DD024658 | CCDC9 |
| AMEX60DD047495 | AMEX60DD047495 |
| AMEX60DD039523 | AMEX60DD039523 |
| AMEX60DD018266 | LOC114552212[nr] |
| AMEX60DD047563 | AMEX60DD047563 |
| AMEX60DD024365 | SUPT5H |
| AMEX60DD005305 | ACP2 |
| AMEX60DD022007 | KIAA1143 |
| AMEX60DD036469 | TJAP1 |
| AMEX60DDU001020813 | AMEX60DDU001020813 |
| AMEX60DD006559 | PWP1 |
| AMEX60DDU001041742 | LOC108698892[nr]\|NYNRIN[hs] |
| AMEX60DDU001024129 | AMEX60DDU001024129 |
| AMEX60DD041265 | ZNF432[nr]\|PRDM9[hs] |
| AMEX60DD044677 | AMEX60DD044677 |
| AMEX60DD003810 | PSTPIP1 |
| AMEX60DDU001006751 | AMEX60DDU001006751 |
| AMEX60DD029606 | MARCHF9.S[nr]\|MARCHF9[hs] |
| AMEX60DDU001000915 | LOC115396492[nr] |

| | |
|---|---|
| AMEX60DDU001020680 | AMEX60DDU001020680 |
| AMEX60DDU001033364 | AMEX60DDU001033364 |
| AMEX60DDU001006032 | AMEX60DDU001006032 |
| AMEX60DD001663 | B3GNT5 |
| AMEX60DDU001031626 | AMEX60DDU001031626 |
| AMEX60DDU001008371 | AMEX60DDU001008371 |
| AMEX60DD001535 | LOC115077145[nr]\|DHRS4[hs] |
| AMEX60DDU001014208 | AMEX60DDU001014208 |
| AMEX60DD024959 | LOC108716695[nr]\|SULT6B1[hs] |
| AMEX60DD024362 | LOC115073251[nr]\|LRFN5[hs] |
| AMEX60DD018368 | AMEX60DD018368 |
| AMEX60DD019744 | AMEX60DD019744 |
| AMEX60DDU001027305 | GSONMT00001955001[nr]\|COLGALT1[hs] |
| AMEX60DD005039 | LOC111606787[nr]\|ENV[hs] |
| AMEX60DDU001017566 | AMEX60DDU001017566 |
| AMEX60DD021185 | AMEX60DD021185 |
| AMEX60DD024778 | AMEX60DD024778 |
| AMEX60DD028023 | AMEX60DD028023 |
| AMEX60DDU001021629 | LOC102461666[nr] |
| AMEX60DD028681 | AMEX60DD028681 |
| AMEX60DD033498 | AMEX60DD033498 |
| AMEX60DDU001025598 | AMEX60DDU001025598 |
| AMEX60DD024028 | RAB43 |
| AMEX60DDU001000391 | AMEX60DDU001000391 |
| AMEX60DDU001002242 | ROHU_019343[nr] |
| AMEX60DDU001005441 | AMEX60DDU001005441 |
| AMEX60DDU001027111 | AMEX60DDU001027111 |
| AMEX60DDU001017694 | LOC110438973[nr] |
| AMEX60DDU001020741 | AMEX60DDU001020741 |
| AMEX60DDU001016467 | AMEX60DDU001016467 |
| AMEX60DDU001035513 | AMEX60DDU001035513 |
| AMEX60DD035038 | AMEX60DD035038 |
| AMEX60DD039855 | CSPP1 |
| AMEX60DDU001029546 | LOC101522528[nr]\|ZNF268[hs] |
| AMEX60DD049405 | AMEX60DD049405 |
| AMEX60DDU001038996 | AMEX60DDU001038996 |
| AMEX60DDU001023543 | AMEX60DDU001023543 |
| AMEX60DD005576 | MED18 |
| AMEX60DD019671 | LOC108794949[nr] |
| AMEX60DDU001027232 | AMEX60DDU001027232 |
| AMEX60DD004686 | AMEX60DD004686 |
| AMEX60DDU001034785 | AMEX60DDU001034785 |
| AMEX60DDU001000368 | AMEX60DDU001000368 |
| AMEX60DD031494 | PYCR1[nr] |
| AMEX60DDU001022540 | AMEX60DDU001022540 |

| | |
| --- | --- |
| AMEX60DDU001017789 | AMEX60DDU001017789 |
| AMEX60DD050974 | RPL12 |
| AMEX60DDU001025947 | AMEX60DDU001025947 |
| AMEX60DDU001009090 | LOC112547415[nr] |
| AMEX60DDU001024869 | AMEX60DDU001024869 |
| AMEX60DDU001034380 | AMEX60DDU001034380 |
| AMEX60DD023240 | CRELD1 |
| AMEX60DDU001030118 | AMEX60DDU001030118 |
| AMEX60DDU001027931 | AMEX60DDU001027931 |
| AMEX60DDU001036886 | AMEX60DDU001036886 |
| AMEX60DDU001040795 | AMEX60DDU001040795 |
| AMEX60DD043337 | LOC115823928[nr]\|KDM4C[hs] |
| AMEX60DDU001024991 | AMEX60DDU001024991 |
| AMEX60DDU001033385 | COL18A1[nr] |
| AMEX60DDU001010213 | LOC102444972[nr] |
| AMEX60DD031545 | AMEX60DD031545 |
| AMEX60DDU001028191 | AMEX60DDU001028191 |
| AMEX60DD017149 | AMEX60DD017149 |
| AMEX60DDU001007726 | NAP1L1.S[nr] |
| AMEX60DDU001040437 | LOC115077192[nr] |
| AMEX60DDU001036837 | AMEX60DDU001036837 |
| AMEX60DDU001041239 | LGALS8 |
| AMEX60DD039561 | TAF4B |
| AMEX60DD050672 | AMEX60DD050672 |
| AMEX60DD023482 | FGD5 |
| AMEX60DDU001004320 | AMEX60DDU001004320 |
| AMEX60DDU001028575 | AMEX60DDU001028575 |
| AMEX60DDU001019220 | LOC112545447[nr] |
| AMEX60DD033735 | SNAP91 |
| AMEX60DDU001011316 | AMEX60DDU001011316 |
| AMEX60DD030684 | MFSD6L |
| AMEX60DD034352 | AHI1 |
| AMEX60DDU001011084 | D4764_16G0004760[nr] |
| AMEX60DD000905 | LOC115100770[nr]\|RABGEF1[hs] |
| AMEX60DDU001025270 | AMEX60DDU001025270 |
| AMEX60DDU001017081 | LOC115076916[nr] |
| AMEX60DD039130 | LAMA1 |
| AMEX60DDU001000952 | AMEX60DDU001000952 |
| AMEX60DDU001018377 | AMEX60DDU001018377 |
| AMEX60DD055764 | LOC107179279[nr]\|KCNH7[hs] |
| AMEX60DD025512 | FAM120C |
| AMEX60DDU001040851 | LOC496091[nr]\|RTL1[hs] |
| AMEX60DDU001032710 | ROHU_019343[nr] |
| AMEX60DDU001015298 | AMEX60DDU001015298 |
| AMEX60DD022738 | AMEX60DD022738 |

| | |
|---|---|
| AMEX60DD037561 | TAF9B[nr]\|TAF9[hs] |
| AMEX60DD031186 | AMEX60DD031186 |
| AMEX60DDU001025872 | AMEX60DDU001025872 |
| AMEX60DDU001023674 | AMEX60DDU001023674 |
| AMEX60DDU001015781 | AMEX60DDU001015781 |
| AMEX60DDU001007767 | LOC104941300[nr]\|KIAA1586[hs] |
| AMEX60DD031492 | SIRT7 |
| AMEX60DD052276 | LOC112113698[nr] |
| AMEX60DDU001042000 | AMEX60DDU001042000 |
| AMEX60DDU001003621 | AMEX60DDU001003621 |
| AMEX60DD027799 | LOC108167109[nr] |
| AMEX60DDU001030340 | LOC106098505[nr]\|LOC100130764[hs] |
| AMEX60DDU001015580 | LOC106599763[nr] |
| AMEX60DDU001010879 | AMEX60DDU001010879 |
| AMEX60DD034865 | PPIL4 |
| AMEX60DDU001017189 | AMEX60DDU001017189 |
| AMEX60DD023597 | ROHU_009882[nr] |
| AMEX60DDU001041407 | AMEX60DDU001041407 |
| AMEX60DDU001014556 | AMEX60DDU001014556 |
| AMEX60DDU001023077 | AMEX60DDU001023077 |
| AMEX60DDU001015502 | AMEX60DDU001015502 |
| AMEX60DDU001018430 | AMEX60DDU001018430 |
| AMEX60DDU001038660 | AMEX60DDU001038660 |
| AMEX60DDU001001344 | AMEX60DDU001001344 |
| AMEX60DD036274 | PYGO2.S[nr]\|PYGO2[hs] |
| AMEX60DDU001041505 | LOC107982707[nr]\|RTL1[hs] |
| AMEX60DD020333 | SBK1 |
| AMEX60DDU001007230 | ROCK1 |
| AMEX60DDU001023641 | HNRNPA1[nr] |
| AMEX60DDU001034980 | AMEX60DDU001034980 |
| AMEX60DDU001019959 | AMEX60DDU001019959 |
| AMEX60DD055204 | LOC101006230[nr]\|GLS[hs] |
| AMEX60DD036489 | AMEX60DD036489 |
| AMEX60DD039425 | MYOM1.S[nr]\|MYOM1[hs] |
| AMEX60DDU001012749 | AMEX60DDU001012749 |
| AMEX60DD054369 | LIG3 |
| AMEX60DDU001016783 | IP6K3[nr] |
| AMEX60DDU001037792 | XELAEV_18000201MG[nr] |
| AMEX60DD055595 | NRF2[nr]\|NFE2L2[hs] |
| AMEX60DD009942 | AMEX60DD009942 |
| AMEX60DD031377 | DPX16_12822[nr]\|LOC105373926[hs] |
| AMEX60DD053800 | LOC115074296[nr]\|INMT[hs] |
| AMEX60DD041580 | LOC115640780[nr]\|TRIM27[hs] |
| AMEX60DDU001026373 | ROHU_000757[nr] |
| AMEX60DD027619 | GDAP1L1 |

| | |
|---|---|
| AMEX60DD032892 | AS27_12644[nr]\|CRISP2[hs] |
| AMEX60DD010282 | LOC107084780[nr]\|RPL19[hs] |
| AMEX60DDU001006272 | LOC113138288[nr] |
| AMEX60DD046154 | AMEX60DD046154 |
| AMEX60DDU001008771 | AMEX60DDU001008771 |
| AMEX60DD051242 | UBE2J2 |
| AMEX60DD000224 | TOP3B |
| AMEX60DD020313 | SLX4 |
| AMEX60DDU001034937 | VMD2[nr] |
| AMEX60DDU001006680 | LOC113052382[nr]\|NYNRIN[hs] |
| AMEX60DD039808 | YTHDF3[nr]\|YTHDF2[hs] |
| AMEX60DDU001038419 | AMEX60DDU001038419 |
| AMEX60DD004162 | LOC109687556[nr]\|POLG[hs] |
| AMEX60DD056466 | PRDM9[nr]\|ZNF84[hs] |
| AMEX60DD054407 | LOC107589444[nr]\|EEF1A1[hs] |
| AMEX60DDU001042239 | AMEX60DDU001042239 |
| AMEX60DD019540 | LOC107124287[nr]\|CYB5RL[hs] |
| AMEX60DDU001006853 | AMEX60DDU001006853 |
| AMEX60DDU001039035 | LOC112543511[nr] |
| AMEX60DDU001022290 | AMEX60DDU001022290 |
| AMEX60DD009673 | SMARCD2 |
| AMEX60DD042591 | MCTP1 |
| AMEX60DD005009 | NAV2 |
| AMEX60DD014220 | KDM4B |
| AMEX60DD001137 | AMEX60DD001137 |
| AMEX60DD049868 | LAMTOR1 |
| AMEX60DD026338 | ZNF300[nr] |
| AMEX60DDU001014752 | AMEX60DDU001014752 |
| AMEX60DD043664 | MOB1B |
| AMEX60DDU001031454 | LOC115400030[nr] |
| AMEX60DD014071 | AMEX60DD014071 |
| AMEX60DD014818 | AMEX60DD014818 |
| AMEX60DD017370 | AMEX60DD017370 |
| AMEX60DD019758 | AMEX60DD019758 |
| AMEX60DD031459 | AMEX60DD031459 |
| AMEX60DDU001005826 | SEPSECS |
| AMEX60DD052489 | TFAM[nr] |
| AMEX60DD002782 | LOC102696460[nr] |
| AMEX60DD040017 | RALYL |
| AMEX60DD040473 | AMEX60DD040473 |
| AMEX60DDU001025622 | AMEX60DDU001025622 |
| AMEX60DD055808 | PKP4 |
| AMEX60DDU001028083 | PARPI_0030662[nr] |
| AMEX60DD026792 | PTPN6 |
| AMEX60DD000529 | LOC111559199[nr] |

| | |
|---|---|
| AMEX60DDU001031556 | AMEX60DDU001031556 |
| AMEX60DD010079 | FKBP10 |
| AMEX60DD019555 | LRRC42 |
| AMEX60DD016940 | PDCD5 |
| AMEX60DDU001005279 | AMEX60DDU001005279 |
| AMEX60DDU001009138 | UY3_13263[nr] |
| AMEX60DDU001000699 | AMEX60DDU001000699 |
| AMEX60DDU001012908 | LOC104556750[nr]\|EPHA7[hs] |
| AMEX60DD038811 | TRIO |
| AMEX60DDU001034644 | AMEX60DDU001034644 |
| AMEX60DDU001006572 | AMEX60DDU001006572 |
| AMEX60DDU001019145 | MTMR6 |
| AMEX60DDU001031883 | AMEX60DDU001031883 |
| AMEX60DDU001003252 | AMEX60DDU001003252 |
| AMEX60DDU001012531 | AMEX60DDU001012531 |
| AMEX60DD003697 | MYO5A |
| AMEX60DDU001002477 | LOC106572279[nr] |
| AMEX60DD028015 | AMEX60DD028015 |
| AMEX60DD008908 | AMEX60DD008908 |
| AMEX60DDU001040087 | LOC108698892[nr]\|NYNRIN[hs] |
| AMEX60DDU001026023 | AMEX60DDU001026023 |
| AMEX60DD054710 | TRIP13 |
| AMEX60DDU001029473 | AMEX60DDU001029473 |
| AMEX60DD019978 | LOC115088534[nr]\|HARBI1[hs] |
| AMEX60DD027966 | FBRS[nr]\|AUTS2[hs] |
| AMEX60DDU001029543 | AMEX60DDU001029543 |
| AMEX60DDU001003713 | AMEX60DDU001003713 |
| AMEX60DDU001037485 | AMEX60DDU001037485 |
| AMEX60DDU001035416 | AMEX60DDU001035416 |
| AMEX60DDU001021562 | AMEX60DDU001021562 |
| AMEX60DDU001030638 | AMEX60DDU001030638 |
| AMEX60DD004788 | WEE1 |
| AMEX60DDU001016421 | AMEX60DDU001016421 |
| AMEX60DDU001019274 | AMEX60DDU001019274 |
| AMEX60DD008538 | TMEM183A |
| AMEX60DDU001004243 | AMEX60DDU001004243 |
| AMEX60DD033900 | AMEX60DD033900 |
| AMEX60DDU001033814 | AMEX60DDU001033814 |
| AMEX60DDU001021301 | AMEX60DDU001021301 |
| AMEX60DD043085 | CDC37L1 |
| AMEX60DD000416 | LOC115480918[nr]\|CCDC74A[hs] |
| AMEX60DD026206 | AGAP3 |
| AMEX60DD024020 | RAF1 |
| AMEX60DD024716 | ARHGAP35 |
| AMEX60DDU001034068 | LOC110438149[nr] |

| | |
|---|---|
| AMEX60DD027268 | TUBB1[nr]\|TUBB3[hs] |
| AMEX60DD039344 | DSEL |
| AMEX60DD037751 | XKRX |
| AMEX60DDU001037027 | AMEX60DDU001037027 |
| AMEX60DDU001011846 | AMEX60DDU001011846 |
| AMEX60DD051745 | TLL2 |
| AMEX60DDU001006109 | AMEX60DDU001006109 |
| AMEX60DD045893 | EVC2 |
| AMEX60DD020671 | CUNH16ORF91[nr]\|C16ORF91[hs] |
| AMEX60DD006716 | LOC102940483[nr] |
| AMEX60DD046415 | IG100492381[nr] |
| AMEX60DDU001020097 | AMEX60DDU001020097 |
| AMEX60DD038880 | GNAL |
| AMEX60DD020314 | AMEX60DD020314 |
| AMEX60DDU001002239 | AMEX60DDU001002239 |
| AMEX60DD007554 | LOC114595149[nr] |
| AMEX60DD046032 | LOC112547415[nr] |
| AMEX60DDU001025165 | LOC115407143[nr] |
| AMEX60DD006788 | LOC115478127[nr]\|ENDOU[hs] |
| AMEX60DDU001011986 | AB205_0134110[nr] |
| AMEX60DD015564 | GFOD2 |
| AMEX60DDU001005403 | AMEX60DDU001005403 |
| AMEX60DDU001029376 | AMEX60DDU001029376 |
| AMEX60DD037849 | AMEX60DD037849 |
| AMEX60DDU001020237 | AMEX60DDU001020237 |
| AMEX60DDU001021381 | AMEX60DDU001021381 |
| AMEX60DD031938 | LOC115464899[nr]\|NFIL3[hs] |
| AMEX60DD005583 | AMEX60DD005583 |
| AMEX60DD010195 | SNX11 |
| AMEX60DDU001022053 | AMEX60DDU001022053 |
| AMEX60DD019661 | LOC115483906[nr]\|AGBL4[hs] |
| AMEX60DD038211 | LOC102351696[nr] |
| AMEX60DDU001020989 | AMEX60DDU001020989 |
| AMEX60DDU001028386 | AMEX60DDU001028386 |
| AMEX60DDU001004850 | VLDLR |
| AMEX60DD043693 | AMEX60DD043693 |
| AMEX60DD011651 | AMEX60DD011651 |
| AMEX60DD026074 | MAP4 |
| AMEX60DD010938 | LOC102360945[nr]\|C6ORF136[hs] |
| AMEX60DD054052 | ZNF879[nr]\|ZNF354A[hs] |
| AMEX60DDU001032435 | AMEX60DDU001032435 |
| AMEX60DD003264 | LOC113178651[nr] |
| AMEX60DD049645 | SYTL2 |
| AMEX60DD025155 | LOC115480387[nr]\|CTSW[hs] |
| AMEX60DD053751 | AMEX60DD053751 |

| | |
|---|---|
| AMEX60DDU001018189 | AMEX60DDU001018189 |
| AMEX60DD041445 | LOC115079566[nr]\|ACSBG2[hs] |
| AMEX60DD048188 | TM9SF2 |
| AMEX60DDU001007354 | LOC112547415[nr] |
| AMEX60DDU001011615 | AKAP13[nr] |
| AMEX60DDU001016087 | AMEX60DDU001016087 |
| AMEX60DD006363 | IRAK4 |
| AMEX60DD029988 | CCNT1 |
| AMEX60DD036053 | DR999_PMT18695[nr]\|NEK2[hs] |
| AMEX60DDU001030108 | LOC113748120[nr] |
| AMEX60DD001304 | MRPS24 |
| AMEX60DD005588 | LOC114601501[nr]\|FCN1[hs] |
| AMEX60DD054929 | CRPPA[nr] |
| AMEX60DDU001025188 | AMEX60DDU001025188 |
| AMEX60DDU001015245 | AMEX60DDU001015245 |
| AMEX60DDU001026353 | AMEX60DDU001026353 |
| AMEX60DD049904 | STIM1 |
| AMEX60DD016480 | AMEX60DD016480 |
| AMEX60DDU001037381 | LOC102461666[nr] |
| AMEX60DD012112 | SUSD6 |
| AMEX60DDU001008339 | SYNJ1.L[nr] |
| AMEX60DD026349 | AMEX60DD026349 |
| AMEX60DDU001025705 | AMEX60DDU001025705 |
| AMEX60DDU001016725 | LOC102367500[nr] |
| AMEX60DDU001035308 | AMEX60DDU001035308 |
| AMEX60DD003828 | CPEB1[nr] |
| AMEX60DDU001016171 | AMEX60DDU001016171 |
| AMEX60DDU001035313 | AMEX60DDU001035313 |
| AMEX60DDU001033919 | LOC106702273[nr]\|ENV[hs] |
| AMEX60DD010292 | MED1 |
| AMEX60DD043419 | SMIM27[nr] |
| AMEX60DDU001016215 | AMEX60DDU001016215 |
| AMEX60DD022629 | AMEX60DD022629 |
| AMEX60DD052295 | LOC500960[nr] |
| AMEX60DDU001041952 | AMEX60DDU001041952 |
| AMEX60DDU001037164 | LOC115469110[nr] |
| AMEX60DD055335 | LOC115474743[nr] |
| AMEX60DDU001003203 | LOC112543511[nr] |
| AMEX60DDU001024368 | AMEX60DDU001024368 |
| AMEX60DDU001037289 | AMEX60DDU001037289 |
| AMEX60DD017836 | LOC103367675[nr]\|GNAO1[hs] |
| AMEX60DDU001041307 | GINS3 |
| AMEX60DD051512 | AMEX60DD051512 |
| AMEX60DDU001039194 | AMEX60DDU001039194 |
| AMEX60DD039731 | DR999_PMT05396[nr] |

| | |
|---|---|
| AMEX60DD036281 | AMEX60DD036281 |
| AMEX60DDU001010315 | AMEX60DDU001010315 |
| AMEX60DD020582 | MARF1 |
| AMEX60DDU001032080 | AMEX60DDU001032080 |
| AMEX60DDU001031591 | AMEX60DDU001031591 |
| AMEX60DDU001029524 | AMEX60DDU001029524 |
| AMEX60DDU001001569 | AMEX60DDU001001569 |
| AMEX60DD053585 | AMEX60DD053585 |
| AMEX60DD036047 | AMEX60DD036047 |
| AMEX60DD022072 | AMEX60DD022072 |
| AMEX60DD010947 | LOC114595149[nr] |
| AMEX60DD032369 | AMEX60DD032369 |
| AMEX60DD045366 | EOD39_2771[nr]\|CDKN2AIP[hs] |
| AMEX60DD033228 | AMEX60DD033228 |
| AMEX60DD026694 | LOC102568417[nr] |
| AMEX60DD000188 | AMEX60DD000188 |
| AMEX60DD015532 | AMEX60DD015532 |
| AMEX60DD013762 | MIER2 |
| AMEX60DD016449 | LOC115080853[nr]\|ZNF581[hs] |
| AMEX60DD006051 | LOC112975582[nr]\|MTMR9[hs] |
| AMEX60DD028356 | PAGR1 |
| AMEX60DDU001008306 | AMEX60DDU001008306 |
| AMEX60DD030948 | NAT9 |
| AMEX60DDU001002969 | LOC102461666[nr] |
| AMEX60DDU001006922 | LOC115082327[nr]\|CCAR2[hs] |
| AMEX60DDU001006815 | N/A |
| AMEX60DD036462 | LOC115086673[nr]\|ABCC10[hs] |
| AMEX60DDU001006991 | AMEX60DDU001006991 |
| AMEX60DD014702 | LOC115096365[nr] |
| AMEX60DDU001022255 | LOC102461666[nr] |
| AMEX60DDU001016948 | AMEX60DDU001016948 |
| AMEX60DD042310 | BHMT |
| AMEX60DDU001035616 | LOC106733006[nr] |
| AMEX60DD007350 | ROHU_009640[nr]\|TMEM17[hs] |
| AMEX60DD008080 | MKLN1 |
| AMEX60DDU001030656 | LOC114020782[nr] |
| AMEX60DDU001014736 | AMEX60DDU001014736 |
| AMEX60DDU001023113 | AMEX60DDU001023113 |
| AMEX60DDU001039966 | AMEX60DDU001039966 |
| AMEX60DDU001028866 | AMEX60DDU001028866 |
| AMEX60DDU001017129 | AMEX60DDU001017129 |
| AMEX60DD043797 | LOC115088534[nr]\|HARBI1[hs] |
| AMEX60DDU001010864 | ROHU_010634[nr] |
| AMEX60DDU001022818 | ZGC:158463[nr] |
| AMEX60DDU001016351 | LMBR1 |

| | |
| --- | --- |
| AMEX60DD049056 | ZC3H13 |
| AMEX60DDU001016305 | AMEX60DDU001016305 |
| AMEX60DD047410 | GABPA |
| AMEX60DDU001040435 | AMEX60DDU001040435 |
| AMEX60DDU001016620 | LOC103278924[nr] |
| AMEX60DDU001007643 | E1301_TTI003913[nr] |
| AMEX60DD022911 | LOC107106186[nr] |
| AMEX60DDU001032554 | LOC102461666[nr] |
| AMEX60DDU001015991 | AMEX60DDU001015991 |
| AMEX60DD023182 | GXYLT2 |
| AMEX60DDU001008526 | AMEX60DDU001008526 |
| AMEX60DD055369 | AMEX60DD055369 |
| AMEX60DD010857 | AMEX60DD010857 |
| AMEX60DD054991 | BMPR2 |
| AMEX60DDU001009443 | AMEX60DDU001009443 |
| AMEX60DD051634 | SEC31B |
| AMEX60DD007423 | MPG[nr] |
| AMEX60DD000921 | LOC102567000[nr]\|OASL[hs] |
| AMEX60DD007976 | RBM28.L[nr]\|RBM28[hs] |
| AMEX60DD014020 | AMEX60DD014020 |
| AMEX60DD025564 | ABCD1 |
| AMEX60DD007989 | AMEX60DD007989 |
| AMEX60DDU001018704 | AMEX60DDU001018704 |
| AMEX60DD034979 | NOX3[nr]\|NOX1[hs] |
| AMEX60DD054001 | ESAM |
| AMEX60DDU001035036 | AMEX60DDU001035036 |
| AMEX60DDU001027671 | AMEX60DDU001027671 |
| AMEX60DD053002 | PCGF6 |
| AMEX60DD004739 | LOC100190416[nr]\|PSMA1[hs] |
| AMEX60DDU001009827 | AMEX60DDU001009827 |
| AMEX60DD044357 | AMEX60DD044357 |
| AMEX60DD030273 | AMEX60DD030273 |
| AMEX60DDU001027071 | AMEX60DDU001027071 |
| AMEX60DDU001032298 | AMEX60DDU001032298 |
| AMEX60DDU001012636 | AMEX60DDU001012636 |
| AMEX60DD048605 | GPC6 |
| AMEX60DDU001039171 | AMEX60DDU001039171 |
| AMEX60DD031120 | BPTF |
| AMEX60DDU001021667 | AMEX60DDU001021667 |
| AMEX60DDU001036205 | AMEX60DDU001036205 |
| AMEX60DD033961 | AMEX60DD033961 |
| AMEX60DD011366 | LOC112543511[nr] |
| AMEX60DD018733 | AMEX60DD018733 |
| AMEX60DD000872 | AMEX60DD000872 |
| AMEX60DD045591 | AMEX60DD045591 |

| | |
|---|---|
| AMEX60DD004883 | AMEX60DD004883 |
| AMEX60DDU001007405 | AMEX60DDU001007405 |
| AMEX60DDU001035253 | AMEX60DDU001035253 |
| AMEX60DDU001009601 | AMEX60DDU001009601 |
| AMEX60DDU001001599 | PARPI_0003989[nr] |
| AMEX60DD001492 | DVL3 |
| AMEX60DD000128 | PPIL2 |
| AMEX60DD045790 | AMEX60DD045790 |
| AMEX60DDU001029997 | AMEX60DDU001029997 |
| AMEX60DD016569 | ZNF423 |
| AMEX60DDU001033901 | LOC108708171[nr] |
| AMEX60DD028699 | TGM2 |
| AMEX60DD030755 | TNRC6C |
| AMEX60DD004655 | AMEX60DD004655 |
| AMEX60DDU001011582 | AMEX60DDU001011582 |
| AMEX60DD040138 | INTS8 |
| AMEX60DDU001009791 | AMEX60DDU001009791 |
| AMEX60DDU001030190 | AMEX60DDU001030190 |
| AMEX60DDU001009381 | AMEX60DDU001009381 |
| AMEX60DDU001004948 | AMEX60DDU001004948 |
| AMEX60DDU001023322 | AMEX60DDU001023322 |
| AMEX60DDU001003866 | AMEX60DDU001003866 |
| AMEX60DD031123 | XELAEV_18002097MG[nr] |
| AMEX60DDU001016686 | AMEX60DDU001016686 |
| AMEX60DD044062 | LOC113837993[nr] |
| AMEX60DD004842 | AMEX60DD004842 |
| AMEX60DD039302 | LOC105357518[nr] |
| AMEX60DDU001027388 | AMEX60DDU001027388 |
| AMEX60DD000342 | AMEX60DD000342 |
| AMEX60DD012674 | AMEX60DD012674 |
| AMEX60DDU001004805 | PARPI_0000682[nr] |
| AMEX60DDU001000317 | XELAEV_18004848MG[nr] |
| AMEX60DD006964 | LOC106702022[nr] |
| AMEX60DD029778 | DTX3 |
| AMEX60DDU001013475 | AMEX60DDU001013475 |
| AMEX60DD046174 | AMEX60DD046174 |
| AMEX60DDU001041312 | AMEX60DDU001041312 |
| AMEX60DDU001033608 | AMEX60DDU001033608 |
| AMEX60DD040957 | LOC114199491[nr]\|ZNF84[hs] |
| AMEX60DDU001014952 | AMEX60DDU001014952 |
| AMEX60DDU001026465 | AMEX60DDU001026465 |
| AMEX60DD034224 | SAMD5 |
| AMEX60DD015061 | CUNH1ORF43[nr]\|C1ORF43[hs] |
| AMEX60DDU001029674 | AMEX60DDU001029674 |
| AMEX60DDU001010081 | AMEX60DDU001010081 |

| | |
| --- | --- |
| AMEX60DD012349 | AMEX60DD012349 |
| AMEX60DDU001020349 | AMEX60DDU001020349 |
| AMEX60DD038908 | AMEX60DD038908 |
| AMEX60DD030498 | RBX1 |
| AMEX60DD000893 | AMEX60DD000893 |
| AMEX60DDU001009592 | AMEX60DDU001009592 |
| AMEX60DDU001007399 | AMEX60DDU001007399 |
| AMEX60DDU001020666 | LOC113489227[nr]\|KRT12[hs] |
| AMEX60DD003301 | EIF3A.S[nr]\|EIF3A[hs] |
| AMEX60DDU001028345 | AMEX60DDU001028345 |
| AMEX60DD020372 | LOC107110648[nr] |
| AMEX60DDU001000945 | LOC106732742[nr] |
| AMEX60DD023048 | PRDM9 |
| AMEX60DD003766 | GALK2 |
| AMEX60DDU001039809 | LOC102352108[nr] |
| AMEX60DDU001007985 | AMEX60DDU001007985 |
| AMEX60DD046420 | LOC114595149[nr] |
| AMEX60DD002806 | XPO7 |
| AMEX60DDU001011484 | AMEX60DDU001011484 |
| AMEX60DD017088 | AMEX60DD017088 |
| AMEX60DD027038 | DPX16_21124[nr] |
| AMEX60DD032075 | LOC115082146[nr]\|C3[hs] |
| AMEX60DD010211 | SCRN2 |
| AMEX60DDU001019976 | AMEX60DDU001019976 |
| AMEX60DDU001009532 | LOC102461666[nr] |
| AMEX60DDU001039938 | LOC105357518[nr]\|LOC105373926[hs] |
| AMEX60DD034810 | LOC112060941[nr]\|ZNF250[hs] |
| AMEX60DDU001037119 | AMEX60DDU001037119 |
| AMEX60DD043488 | UBXN8 |
| AMEX60DDU001034951 | AMEX60DDU001034951 |
| AMEX60DDU001005308 | DHX36.S[nr] |
| AMEX60DD052378 | ATP13A2 |
| AMEX60DD053728 | AMEX60DD053728 |
| AMEX60DDU001035581 | AMEX60DDU001035581 |
| AMEX60DD051516 | NOL9 |
| AMEX60DD036068 | NSL1 |
| AMEX60DDU001009801 | XELAEV_18003523MG[nr] |
| AMEX60DD008048 | DR999_PMT18307[nr]\|MEST[hs] |
| AMEX60DD040204 | POLR2K |
| AMEX60DDU001024003 | UY3_18610[nr]\|KIAA1702[hs] |
| AMEX60DD025131 | CD248 |
| AMEX60DD030523 | PDE6H |
| AMEX60DDU001039908 | AMEX60DDU001039908 |
| AMEX60DDU001004795 | E1301_TTI003913[nr] |
| AMEX60DDU001007816 | AMEX60DDU001007816 |

| | |
| --- | --- |
| AMEX60DD004689 | ASZ78_002448[nr]\|KCNC1[hs] |
| AMEX60DDU001038195 | LOC115370421[nr] |
| AMEX60DD044440 | AMEX60DD044440 |
| AMEX60DD017039 | XB5750836.S[nr]\|CDH1[hs] |
| AMEX60DD031170 | AMEX60DD031170 |
| AMEX60DD021637 | UBE3C |
| AMEX60DDU001019532 | AMEX60DDU001019532 |
| AMEX60DD010717 | VWA7 |
| AMEX60DD056151 | LOC104159717[nr]\|CNTNAP5[hs] |
| AMEX60DDU001019363 | AMEX60DDU001019363 |
| AMEX60DD044082 | AMEX60DD044082 |
| AMEX60DD044500 | THAP2 |
| AMEX60DDU001030195 | AMEX60DDU001030195 |
| AMEX60DD042228 | CWC27 |
| AMEX60DDU001008459 | LOC112544649[nr] |
| AMEX60DDU001038164 | AMEX60DDU001038164 |
| AMEX60DD024500 | LOC101936617[nr]\|CYP2F1[hs] |
| AMEX60DD027652 | E1301_TTI003913[nr]\|LOC340211[hs] |
| AMEX60DDU001025688 | AMEX60DDU001025688 |
| AMEX60DDU001039587 | AMEX60DDU001039587 |
| AMEX60DDU001020164 | PARPI_0006348[nr] |
| AMEX60DDU001029110 | PARP4 |
| AMEX60DDU001015628 | AMEX60DDU001015628 |
| AMEX60DD034245 | LOC112954924[nr]\|VNN3[hs] |
| AMEX60DDU001037084 | AMEX60DDU001037084 |
| AMEX60DD005417 | AMEX60DD005417 |
| AMEX60DD030706 | AMEX60DD030706 |
| AMEX60DD046817 | AMEX60DD046817 |
| AMEX60DD015397 | LOC112547415[nr] |
| AMEX60DDU001004534 | AMEX60DDU001004534 |
| AMEX60DD053858 | C2CD2L |
| AMEX60DDU001020288 | LOC112545658[nr] |
| AMEX60DD031137 | AMEX60DD031137 |
| AMEX60DD009475 | ACIN1 |
| AMEX60DD008588 | CELSR2[nr] |
| AMEX60DD054617 | AMEX60DD054617 |
| AMEX60DDU001013158 | AMEX60DDU001013158 |
| AMEX60DDU001005686 | AMEX60DDU001005686 |
| AMEX60DDU001028350 | AMEX60DDU001028350 |
| AMEX60DDU001006640 | AMEX60DDU001006640 |
| AMEX60DD055961 | R3HDM1 |
| AMEX60DD044771 | SCLT1 |
| AMEX60DDU001000871 | AMEX60DDU001000871 |
| AMEX60DD004870 | DR999_PMT05301[nr]\|SPON1[hs] |
| AMEX60DDU001026690 | AMEX60DDU001026690 |

| | |
|---|---|
| AMEX60DD053722 | AMEX60DD053722 |
| AMEX60DD008081 | MKLN1 |
| AMEX60DDU001005605 | AMEX60DDU001005605 |
| AMEX60DDU001041542 | PARPI_0025686[nr] |
| AMEX60DDU001029004 | AMEX60DDU001029004 |
| AMEX60DDU001008648 | LOC112842973[nr] |
| AMEX60DD000911 | SELENOM |
| AMEX60DD045879 | LOC113070787[nr]\|RPLP0[hs] |
| AMEX60DD000618 | DIABLO |
| AMEX60DDU001035751 | AMEX60DDU001035751 |
| AMEX60DDU001040723 | AMEX60DDU001040723 |
| AMEX60DDU001033689 | POL[nr] |
| AMEX60DD034259 | AMEX60DD034259 |
| AMEX60DD048250 | UPF3A |
| AMEX60DDU001029272 | AMEX60DDU001029272 |
| AMEX60DD005511 | LOC101940250[nr]\|RAB39B[hs] |
| AMEX60DD051727 | AMEX60DD051727 |
| AMEX60DD054837 | AMEX60DD054837 |
| AMEX60DD035796 | LOC115086984[nr]\|SPTLC3[hs] |
| AMEX60DDU001020845 | L3MBTL1 |
| AMEX60DD048154 | AMEX60DD048154 |
| AMEX60DD054346 | TMEM132E |
| AMEX60DDU001019563 | LOC107289552[nr]\|GIN1[hs] |
| AMEX60DDU001038213 | AMEX60DDU001038213 |
| AMEX60DD023739 | ARHGEF3 |
| AMEX60DDU001011417 | UY3_00202[nr] |
| AMEX60DD016666 | LOC114657772[nr]\|UQCRFS1[hs] |
| AMEX60DDU001000682 | LOC103366596[nr] |
| AMEX60DD029744 | AMEX60DD029744 |
| AMEX60DD014172 | FAM32A |
| AMEX60DD034580 | AMEX60DD034580 |
| AMEX60DD028582 | DYNLRB1[nr] |
| AMEX60DDU001013730 | AMEX60DDU001013730 |
| AMEX60DD025705 | AMEX60DD025705 |
| AMEX60DD029559 | AMEX60DD029559 |
| AMEX60DD030981 | AMEX60DD030981 |
| AMEX60DDU001029703 | XELAEV_18045817MG[nr] |
| AMEX60DDU001025651 | AMEX60DDU001025651 |
| AMEX60DD030293 | AB205_0109980[nr]\|GABRB2[hs] |
| AMEX60DD045411 | UFSP2 |
| AMEX60DDU001010175 | LOC115533546[nr] |
| AMEX60DDU001024389 | AMEX60DDU001024389 |
| AMEX60DDU001016999 | LOC114595149[nr] |
| AMEX60DD051871 | FAM241B.L[nr]\|FAM241B[hs] |
| AMEX60DDU001039792 | AMEX60DDU001039792 |

| | |
| --- | --- |
| AMEX60DD037649 | AMEX60DD037649 |
| AMEX60DDU001014790 | AMEX60DDU001014790 |
| AMEX60DDU001010778 | AMEX60DDU001010778 |
| AMEX60DDU001013208 | AMEX60DDU001013208 |
| AMEX60DD028320 | AMEX60DD028320 |
| AMEX60DD028973 | CXCL14.L[nr]\|CXCL14[hs] |
| AMEX60DD019707 | FOXD2[nr]\|FOXD1[hs] |
| AMEX60DD019240 | SLC44A5 |
| AMEX60DDU001017447 | AMEX60DDU001017447 |
| AMEX60DD015845 | AMEX60DD015845 |
| AMEX60DD055255 | GTF3C3 |
| AMEX60DD049505 | AMEX60DD049505 |
| AMEX60DD055737 | AMEX60DD055737 |
| AMEX60DD020124 | AMEX60DD020124 |
| AMEX60DD000817 | ANKRD13A |
| AMEX60DD055303 | LOC107299202[nr]\|NCKAP1[hs] |
| AMEX60DDU001002695 | NDUFB5 |
| AMEX60DD023899 | LOC113747646[nr] |
| AMEX60DDU001015639 | AMEX60DDU001015639 |
| AMEX60DDU001025000 | LOC115088534[nr]\|HARBI1[hs] |
| AMEX60DD051123 | AMEX60DD051123 |
| AMEX60DD056444 | LOC107500405[nr]\|ZNF551[hs] |
| AMEX60DD035811 | AMEX60DD035811 |
| AMEX60DDU001000991 | AMEX60DDU001000991 |
| AMEX60DD042243 | AMEX60DD042243 |
| AMEX60DDU001040552 | AMEX60DDU001040552 |
| AMEX60DDU001017987 | LOC115094273[nr] |
| AMEX60DDU001003783 | AMEX60DDU001003783 |
| AMEX60DD028498 | LOC109202383[nr]\|GIN1[hs] |
| AMEX60DD034988 | SCAF8 |
| AMEX60DDU001007275 | AMEX60DDU001007275 |
| AMEX60DDU001034274 | E1301_TTI013651[nr] |
| AMEX60DDU001019839 | AMEX60DDU001019839 |
| AMEX60DD050266 | AMEX60DD050266 |
| AMEX60DDU001037737 | AMEX60DDU001037737 |
| AMEX60DD040060 | AMEX60DD040060 |
| AMEX60DD020410 | CRAMP1 |
| AMEX60DD038288 | AMEX60DD038288 |
| AMEX60DD053629 | TIRAP |
| AMEX60DD007717 | AMEX60DD007717 |
| AMEX60DD026770 | AMEX60DD026770 |
| AMEX60DDU001038943 | LOC102444972[nr] |
| AMEX60DDU001039089 | AMEX60DDU001039089 |
| AMEX60DD041132 | LOC108803191[nr]\|ZNF268[hs] |
| AMEX60DDU001000331 | AMEX60DDU001000331 |

| | |
|---|---|
| AMEX60DDU001024025 | AMEX60DDU001024025 |
| AMEX60DDU001018701 | AMEX60DDU001018701 |
| AMEX60DD024320 | LOC102352903[nr]\|ZFP36L1[hs] |
| AMEX60DDU001003918 | UY3_00081[nr] |
| AMEX60DDU001039699 | AMEX60DDU001039699 |
| AMEX60DD034723 | AMEX60DD034723 |
| AMEX60DDU001031654 | AMEX60DDU001031654 |
| AMEX60DDU001003780 | AMEX60DDU001003780 |
| AMEX60DDU001028497 | AMEX60DDU001028497 |
| AMEX60DD031048 | RAB11FIP4 |
| AMEX60DD054243 | AMEX60DD054243 |
| AMEX60DDU001013398 | AMEX60DDU001013398 |
| AMEX60DD015730 | AMEX60DD015730 |
| AMEX60DDU001033563 | AMEX60DDU001033563 |
| AMEX60DDU001019090 | AMEX60DDU001019090 |
| AMEX60DD041796 | AMEX60DD041796 |
| AMEX60DD052967 | AMEX60DD052967 |
| AMEX60DD023727 | AMEX60DD023727 |
| AMEX60DD033004 | AMEX60DD033004 |
| AMEX60DD006083 | LOC115073545[nr]\|BSDC1[hs] |
| AMEX60DDU001001984 | LOC108793937[nr] |
| AMEX60DD012376 | AMEX60DD012376 |
| AMEX60DDU001029879 | AMEX60DDU001029879 |
| AMEX60DDU001036119 | AMEX60DDU001036119 |
| AMEX60DDU001004371 | LOC106731654[nr] |
| AMEX60DD000053 | LOC110222103[nr]\|UBC[hs] |
| AMEX60DD018872 | TTLL7 |
| AMEX60DDU001027319 | AMEX60DDU001027319 |
| AMEX60DD038353 | PSMG4 |
| AMEX60DD053283 | NSMCE4A |
| AMEX60DDU001008497 | AMEX60DDU001008497 |
| AMEX60DD007331 | LOC115075150[nr]\|ACTG1[hs] |
| AMEX60DDU001027215 | AMEX60DDU001027215 |
| AMEX60DD039775 | NSMAF |
| AMEX60DD053811 | AMEX60DD053811 |
| AMEX60DD021033 | MBD1[nr] |
| AMEX60DDU001035211 | LOC112451500[nr] |
| AMEX60DD033902 | LOC114595149[nr] |
| AMEX60DD000706 | HECTD4 |
| AMEX60DDU001038210 | D9C73_028124[nr] |
| AMEX60DDU001020379 | AMEX60DDU001020379 |
| AMEX60DDU001035775 | AMEX60DDU001035775 |
| AMEX60DDU001022155 | D9C73_027833[nr] |
| AMEX60DD038989 | ADNP2 |
| AMEX60DD037880 | AMEX60DD037880 |

| | |
|---|---|
| AMEX60DD030714 | OGFOD3 |
| AMEX60DDU001007535 | LOC102461666[nr] |
| AMEX60DD000298 | LOC102939850[nr] |
| AMEX60DDU001029381 | AMEX60DDU001029381 |
| AMEX60DDU001005229 | UY3_00202[nr] |
| AMEX60DD018586 | RBM34 |
| AMEX60DDU001013825 | AMEX60DDU001013825 |
| AMEX60DDU001007105 | AMEX60DDU001007105 |
| AMEX60DDU001019181 | AMEX60DDU001019181 |
| AMEX60DD025345 | AB205_0100290[nr]\|TMEM223[hs] |
| AMEX60DDU001007440 | AMEX60DDU001007440 |
| AMEX60DDU001024978 | AMEX60DDU001024978 |
| AMEX60DD048542 | ARHGAP6 |
| AMEX60DD045989 | ADD1 |
| AMEX60DDU001026933 | AMEX60DDU001026933 |
| AMEX60DDU001020744 | AMEX60DDU001020744 |
| AMEX60DDU001016794 | AMEX60DDU001016794 |
| AMEX60DDU001000790 | LOC112545447[nr] |
| AMEX60DD040332 | SYBU |
| AMEX60DDU001036067 | AMEX60DDU001036067 |
| AMEX60DDU001023914 | AMEX60DDU001023914 |
| AMEX60DDU001028281 | AMEX60DDU001028281 |
| AMEX60DD047332 | AMEX60DD047332 |
| AMEX60DD049448 | ALKBH8 |
| AMEX60DDU001009163 | AMEX60DDU001009163 |
| AMEX60DDU001003763 | AMEX60DDU001003763 |
| AMEX60DD050127 | AMEX60DD050127 |
| AMEX60DDU001023515 | AMEX60DDU001023515 |
| AMEX60DD041821 | MTURN |
| AMEX60DD028116 | TTC5 |
| AMEX60DDU001000665 | AMEX60DDU001000665 |
| AMEX60DD053729 | AMEX60DD053729 |
| AMEX60DDU001015166 | LOC103278924[nr] |
| AMEX60DD023225 | BRPF1 |
| AMEX60DD001324 | PGAM2 |
| AMEX60DDU001000882 | LOC109137026[nr] |
| AMEX60DD023229 | PARPI_0006889[nr]\|TADA3[hs] |
| AMEX60DDU001042060 | AMEX60DDU001042060 |
| AMEX60DD015153 | NR2F5[nr]\|NR2F1[hs] |
| AMEX60DDU001028616 | LOC115371064[nr] |
| AMEX60DD051179 | SPSB1 |
| AMEX60DDU001011437 | AMEX60DDU001011437 |
| AMEX60DD026684 | AMEX60DD026684 |
| AMEX60DDU001016080 | TSC22D2 |
| AMEX60DD004174 | AMEX60DD004174 |

| | |
|---|---|
| AMEX60DD020421 | MRPS34 |
| AMEX60DDU001031586 | DEAF1 |
| AMEX60DD020028 | AMEX60DD020028 |
| AMEX60DDU001042068 | AMEX60DDU001042068 |
| AMEX60DDU001000231 | LOC112545447[nr] |
| AMEX60DD006998 | TRIM24 |
| AMEX60DDU001020412 | AMEX60DDU001020412 |
| AMEX60DD036839 | LOC102939992[nr]\|SESN3[hs] |
| AMEX60DDU001007652 | LOC108715343[nr]\|RTL1[hs] |
| AMEX60DD019677 | LOC115100192[nr]\|AGBL4[hs] |
| AMEX60DD032024 | LOC101937483[nr]\|KCNT2[hs] |
| AMEX60DD045061 | ARFIP1 |
| AMEX60DDU001013897 | AMEX60DDU001013897 |
| AMEX60DDU001036466 | AMEX60DDU001036466 |
| AMEX60DDU001040489 | AMEX60DDU001040489 |
| AMEX60DDU001010344 | AMEX60DDU001010344 |
| AMEX60DD053457 | LOC112547415[nr] |
| AMEX60DD040877 | PRDM9 |
| AMEX60DDU001022521 | AMEX60DDU001022521 |
| AMEX60DD015513 | CNOT1[nr] |
| AMEX60DD043902 | METAP1 |
| AMEX60DDU001030874 | AMEX60DDU001030874 |
| AMEX60DD054917 | RTN4RL1 |
| AMEX60DD006073 | FAM167B[nr]\|FAM167A[hs] |
| AMEX60DDU001013747 | AMEX60DDU001013747 |
| AMEX60DD052534 | SGMS1 |
| AMEX60DD019787 | LRRC41.S[nr]\|LRRC41[hs] |
| AMEX60DDU001026002 | AMEX60DDU001026002 |
| AMEX60DD007721 | CEP290 |
| AMEX60DDU001031276 | UY3_13470[nr] |
| AMEX60DD005591 | LOC115073009[nr]\|CTSV[hs] |
| AMEX60DDU001028477 | AMEX60DDU001028477 |
| AMEX60DD044230 | USP53[hs] |
| AMEX60DD011167 | AMEX60DD011167 |
| AMEX60DD001302 | AMEX60DD001302 |
| AMEX60DDU001032078 | AMEX60DDU001032078 |
| AMEX60DD021593 | AMEX60DD021593 |
| AMEX60DDU001001658 | GSONMT00003985001[nr] |
| AMEX60DDU001029523 | AMEX60DDU001029523 |
| AMEX60DD054814 | TP53I13[nr] |
| AMEX60DDU001026808 | AMEX60DDU001026808 |
| AMEX60DD033948 | ANKRD6 |
| AMEX60DD018829 | DPH5 |
| AMEX60DDU001031354 | N302_14671[nr] |
| AMEX60DD021544 | RHBDF1 |

| | |
|---|---|
| AMEX60DDU001011207 | AMEX60DDU001011207 |
| AMEX60DDU001017515 | AMEX60DDU001017515 |
| AMEX60DD032227 | LOC116050956[nr] |
| AMEX60DDU001030988 | AMEX60DDU001030988 |
| AMEX60DDU001018798 | AMEX60DDU001018798 |
| AMEX60DDU001030763 | AMEX60DDU001030763 |
| AMEX60DD020729 | LOC115393416[nr] |
| AMEX60DD050886 | LOC108698154[nr] |
| AMEX60DDU001009654 | TMEM131 |
| AMEX60DD017773 | LOC115095211[nr]\|DPEP2[hs] |
| AMEX60DDU001010959 | AMEX60DDU001010959 |
| AMEX60DDU001005690 | AMEX60DDU001005690 |
| AMEX60DD038260 | TMEM14C |
| AMEX60DD000175 | AMEX60DD000175 |
| AMEX60DD054320 | AMEX60DD054320 |
| AMEX60DDU001000393 | AMEX60DDU001000393 |
| AMEX60DD055866 | LOC115422500[nr]\|HARBI1[hs] |
| AMEX60DDU001023029 | AMEX60DDU001023029 |
| AMEX60DDU001010204 | LOC115085683[nr] |
| AMEX60DD052459 | ZNF365[nr] |
| AMEX60DDU001002919 | ATP5ME[nr] |
| AMEX60DD007297 | ANKRD13D |
| AMEX60DD033699 | IBTK |
| AMEX60DD037218 | CUL4B |
| AMEX60DD049563 | ANKRD49 |
| AMEX60DDU001011433 | AMEX60DDU001011433 |
| AMEX60DD041273 | LOC100851938[nr]\|PRDM9[hs] |
| AMEX60DD038589 | AMEX60DD038589 |
| AMEX60DD043965 | AMEX60DD043965 |
| AMEX60DDU001038255 | AMEX60DDU001038255 |
| AMEX60DD010756 | LOC115464925[nr]\|TRIM69[hs] |
| AMEX60DD021792 | AMEX60DD021792 |
| AMEX60DD031213 | ANKIB1[hs] |
| AMEX60DD029112 | LOC111947960[nr]\|ZBED1[hs] |
| AMEX60DDU001010254 | UY3_18610[nr] |
| AMEX60DD036823 | D4764_09G0009520[nr] |
| AMEX60DD022046 | LANCL2 |
| AMEX60DD042097 | GZMA |
| AMEX60DD029999 | AMEX60DD029999 |
| AMEX60DDU001008211 | LOC115361035[nr] |
| AMEX60DDU001036292 | MEGF9 |
| AMEX60DDU001040168 | AMEX60DDU001040168 |
| AMEX60DD032014 | TIMM29 |
| AMEX60DDU001028652 | AMEX60DDU001028652 |
| AMEX60DDU001006388 | AMEX60DDU001006388 |

| | |
|---|---|
| AMEX60DDU001022629 | AMEX60DDU001022629 |
| AMEX60DDU001040049 | LOC112433597[nr]\|ENV[hs] |
| AMEX60DD023003 | AB205_0134110[nr] |
| AMEX60DD031285 | LOC112147674[nr]\|RPL38[hs] |
| AMEX60DDU001036227 | AMEX60DDU001036227 |
| AMEX60DDU001035434 | AMEX60DDU001035434 |
| AMEX60DDU001008475 | LOC112547415[nr] |
| AMEX60DD038757 | Z043_102816[nr]\|ADCY2[hs] |
| AMEX60DD025168 | MRPL49 |
| AMEX60DDU001025176 | AMEX60DDU001025176 |
| AMEX60DD019457 | AMEX60DD019457 |
| AMEX60DD000089 | AMEX60DD000089 |
| AMEX60DDU001010434 | PPM1D |
| AMEX60DDU001011809 | AMEX60DDU001011809 |
| AMEX60DD003408 | MAP2K5 |
| AMEX60DD042143 | LOC115082659[nr] |
| AMEX60DD010837 | BRD2[nr] |
| AMEX60DD022382 | PPP1R9A[nr] |
| AMEX60DDU001022337 | AMEX60DDU001022337 |
| AMEX60DDU001011737 | AMEX60DDU001011737 |
| AMEX60DD013721 | AMEX60DD013721 |
| AMEX60DDU001001497 | LOC108712374[nr] |
| AMEX60DD000896 | TTC28 |
| AMEX60DDU001008034 | AMEX60DDU001008034 |
| AMEX60DDU001033216 | AMEX60DDU001033216 |
| AMEX60DDU001020697 | LOC108704594[nr] |
| AMEX60DDU001019673 | AMEX60DDU001019673 |
| AMEX60DDU001012759 | NAP1L1.S[nr] |
| AMEX60DD042807 | LVRN |
| AMEX60DDU001008720 | LOC112545447[nr] |
| AMEX60DDU001007392 | AMEX60DDU001007392 |
| AMEX60DDU001026294 | AMEX60DDU001026294 |
| AMEX60DDU001030298 | AMEX60DDU001030298 |
| AMEX60DD003376 | MAP1A |
| AMEX60DD007263 | LOC115075504[nr]\|APLNR[hs] |
| AMEX60DD051589 | AMEX60DD051589 |
| AMEX60DDU001039428 | AMEX60DDU001039428 |
| AMEX60DDU001015523 | ROHU_008838[nr] |
| AMEX60DDU001002205 | AMEX60DDU001002205 |
| AMEX60DD045144 | AMEX60DD045144 |
| AMEX60DDU001013743 | AMEX60DDU001013743 |
| AMEX60DDU001004244 | AMEX60DDU001004244 |
| AMEX60DDU001009255 | LOC102461666[nr] |
| AMEX60DDU001029637 | AMEX60DDU001029637 |
| AMEX60DDU001033117 | AMEX60DDU001033117 |

| | |
|---|---|
| AMEX60DDU001024101 | AMEX60DDU001024101 |
| AMEX60DD020126 | AMEX60DD020126 |
| AMEX60DD012397 | AMEX60DD012397 |
| AMEX60DD007068 | LOC115089228[nr]\|FBXO7[hs] |
| AMEX60DDU001014185 | AMEX60DDU001014185 |
| AMEX60DD036882 | DLG3 |
| AMEX60DDU001001994 | AMEX60DDU001001994 |
| AMEX60DD001066 | AMEX60DD001066 |
| AMEX60DDU001020009 | LOC112543511[nr] |
| AMEX60DD019284 | LRRC40 |
| AMEX60DDU001022551 | LOC112843268[nr] |
| AMEX60DDU001019786 | LOC115825445[nr] |
| AMEX60DD046544 | AMEX60DD046544 |
| AMEX60DDU001023349 | AMEX60DDU001023349 |
| AMEX60DDU001015239 | LOC107374453[nr] |
| AMEX60DD053298 | ROHU_019343[nr]\|ENV[hs] |
| AMEX60DDU001012003 | AMEX60DDU001012003 |
| AMEX60DDU001001348 | AMEX60DDU001001348 |
| AMEX60DD034506 | LOC113406115[nr]\|LOC105373926[hs] |
| AMEX60DDU001004239 | AMEX60DDU001004239 |
| AMEX60DDU001036565 | MED27 |
| AMEX60DDU001000119 | AMEX60DDU001000119 |
| AMEX60DDU001036966 | DMXL2 |
| AMEX60DDU001020049 | AMEX60DDU001020049 |
| AMEX60DDU001002449 | ROHU_010634[nr] |
| AMEX60DD036230 | AMEX60DD036230 |
| AMEX60DDU001015240 | AMEX60DDU001015240 |
| AMEX60DDU001041906 | AMEX60DDU001041906 |
| AMEX60DD044049 | N/A |
| AMEX60DDU001011002 | LOC102462795[nr] |
| AMEX60DDU001015112 | LOC110438973[nr] |
| AMEX60DD003503 | AMEX60DD003503 |
| AMEX60DDU001024695 | AMEX60DDU001024695 |
| AMEX60DDU001022803 | IP6K3[nr] |
| AMEX60DDU001002549 | LOC104553121[nr]\|LARP4B[hs] |
| AMEX60DDU001006880 | D9C73_028124[nr] |
| AMEX60DD032007 | DOCK6[nr]\|DOCK7[hs] |
| AMEX60DDU001028248 | LOC106702273[nr]\|ENV[hs] |
| AMEX60DD033087 | AMEX60DD033087 |
| AMEX60DD028300 | B2M |
| AMEX60DDU001006542 | LOC112138718[nr] |
| AMEX60DD036799 | LOC108698325[nr]\|FHDC1[hs] |
| AMEX60DDU001018941 | AMEX60DDU001018941 |
| AMEX60DD049332 | SGCG[nr] |
| AMEX60DDU001009962 | AMEX60DDU001009962 |

| | |
|---|---|
| AMEX60DDU001018710 | AMEX60DDU001018710 |
| AMEX60DDU001026300 | AMEX60DDU001026300 |
| AMEX60DDU001034685 | AMEX60DDU001034685 |
| AMEX60DDU001007651 | AMEX60DDU001007651 |
| AMEX60DDU001042185 | AMEX60DDU001042185 |
| AMEX60DDU001003330 | RTL1[hs] |
| AMEX60DDU001032913 | AMEX60DDU001032913 |
| AMEX60DD054844 | LOC115096739[nr]\|TLCD1[hs] |
| AMEX60DDU001013516 | LOC114595149[nr] |
| AMEX60DD050452 | RALGDS |
| AMEX60DD018208 | LOC111723821[nr]\|RABGAP1L[hs] |
| AMEX60DD054098 | CUEDC1 |
| AMEX60DD041828 | SEC11C.L[nr]\|SEC11C[hs] |
| AMEX60DDU001034423 | SMC1B[nr] |
| AMEX60DDU001027934 | LOC111947684[nr] |
| AMEX60DD014973 | THEM4 |
| AMEX60DDU001025458 | CR1-3[nr] |
| AMEX60DD054529 | AMEX60DD054529 |
| AMEX60DDU001012252 | LIN37[nr] |
| AMEX60DDU001033691 | AMEX60DDU001033691 |
| AMEX60DD014724 | ADAMTSL4[nr]\|THSD4[hs] |
| AMEX60DDU001010311 | AMEX60DDU001010311 |
| AMEX60DD036970 | AMEX60DD036970 |
| AMEX60DD045253 | NEK1[hs] |
| AMEX60DDU001003563 | LOC112543511[nr] |
| AMEX60DD027505 | ACOT8 |
| AMEX60DDU001010122 | LOC102461666[nr] |
| AMEX60DDU001007635 | AMEX60DDU001007635 |
| AMEX60DDU001013866 | D4764_19G0003400[nr] |
| AMEX60DDU001005663 | AMEX60DDU001005663 |
| AMEX60DDU001037582 | AMEX60DDU001037582 |
| AMEX60DDU001008011 | LOC113962126[nr]\|PSME4[hs] |
| AMEX60DD025087 | MAP3K11 |
| AMEX60DD043303 | AMEX60DD043303 |
| AMEX60DDU001006457 | LOC108416165[nr]\|HARBI1[hs] |
| AMEX60DD026341 | DUI87_16995[nr]\|A2M[hs] |
| AMEX60DDU001005244 | AMEX60DDU001005244 |
| AMEX60DD051058 | AMEX60DD051058 |
| AMEX60DDU001036108 | AMEX60DDU001036108 |
| AMEX60DD045712 | AMEX60DD045712 |
| AMEX60DDU001006474 | AMEX60DDU001006474 |
| AMEX60DDU001039728 | AMEX60DDU001039728 |
| AMEX60DDU001029937 | AMEX60DDU001029937 |
| AMEX60DD033974 | LOC115097463[nr] |
| AMEX60DDU001000685 | AMEX60DDU001000685 |

| | |
|---|---|
| AMEX60DD008828 | LOC115482080[nr]\|SYCP1[hs] |
| AMEX60DDU001035919 | AMEX60DDU001035919 |
| AMEX60DD004046 | ALPK3 |
| AMEX60DD039414 | CEP76 |
| AMEX60DDU001026253 | AMEX60DDU001026253 |
| AMEX60DDU001024547 | AMEX60DDU001024547 |
| AMEX60DDU001026197 | AMEX60DDU001026197 |
| AMEX60DD017632 | AMEX60DD017632 |
| AMEX60DD005725 | AMEX60DD005725 |
| AMEX60DD031749 | ASF1B |
| AMEX60DD054298 | LOC112547415[nr] |
| AMEX60DD044047 | AMEX60DD044047 |
| AMEX60DDU001030774 | AMEX60DDU001030774 |
| AMEX60DDU001023124 | AMEX60DDU001023124 |
| AMEX60DD021181 | LFNG |
| AMEX60DD021477 | EMP2 |
| AMEX60DD034337 | AMEX60DD034337 |
| AMEX60DD039551 | AMEX60DD039551 |
| AMEX60DDU001000949 | AMEX60DDU001000949 |
| AMEX60DD056635 | LOC114789697[nr]\|ZNF420[hs] |
| AMEX60DDU001028816 | AMEX60DDU001028816 |
| AMEX60DDU001027904 | AMEX60DDU001027904 |
| AMEX60DDU001008105 | MRPL16 |
| AMEX60DDU001014028 | AMEX60DDU001014028 |
| AMEX60DDU001007267 | AMEX60DDU001007267 |
| AMEX60DD030153 | EI555_008468[nr]\|HMGXB3[hs] |
| AMEX60DD028019 | PAQR4 |
| AMEX60DD015241 | CDYL2 |
| AMEX60DD044127 | ELP1 |
| AMEX60DD033020 | AMEX60DD033020 |
| AMEX60DDU001010730 | AMEX60DDU001010730 |
| AMEX60DD020297 | GLIS2[nr] |
| AMEX60DDU001021610 | AMEX60DDU001021610 |
| AMEX60DD030257 | LOC115080057[nr]\|PCDHA8[hs] |
| AMEX60DDU001021554 | AMEX60DDU001021554 |
| AMEX60DDU001040613 | AMEX60DDU001040613 |
| AMEX60DD052485 | FAM13C |
| AMEX60DD030491 | AMEX60DD030491 |
| AMEX60DDU001027455 | AMEX60DDU001027455 |
| AMEX60DDU001021038 | AMEX60DDU001021038 |
| AMEX60DDU001009378 | AMEX60DDU001009378 |
| AMEX60DD029499 | HOXC4 |
| AMEX60DDU001011666 | DUI87_19558[nr]\|FLJ43789[hs] |
| AMEX60DDU001000745 | AMEX60DDU001000745 |
| AMEX60DDU001007813 | AMEX60DDU001007813 |

| | |
| --- | --- |
| AMEX60DDU001012142 | ROHU_035406[nr] |
| AMEX60DD002934 | AMEX60DD002934 |
| AMEX60DDU001012528 | AMEX60DDU001012528 |
| AMEX60DDU001002158 | AMEX60DDU001002158 |
| AMEX60DD021271 | MOSMO |
| AMEX60DD046081 | AMEX60DD046081 |
| AMEX60DDU001027596 | LOC101944505[nr] |
| AMEX60DD049454 | AMEX60DD049454 |
| AMEX60DDU001004693 | AMEX60DDU001004693 |
| AMEX60DD002372 | DZIP1L[nr] |
| AMEX60DDU001010147 | DDIAS |
| AMEX60DDU001008692 | AMEX60DDU001008692 |
| AMEX60DDU001003534 | AMEX60DDU001003534 |
| AMEX60DDU001027423 | AMEX60DDU001027423 |
| AMEX60DDU001029793 | LOC112844208[nr] |
| AMEX60DD055313 | LOC115474829[nr]\|C2ORF69[hs] |
| AMEX60DD032996 | MRPL19.S[nr]\|MRPL19[hs] |
| AMEX60DD050296 | SET |
| AMEX60DD012811 | ACTL6B |
| AMEX60DD053515 | VPS26B.L[nr]\|VPS26B[hs] |
| AMEX60DDU001027530 | LOC115640044[nr]\|ENV[hs] |
| AMEX60DD031552 | LOC115094716[nr]\|ZNF25[hs] |
| AMEX60DDU001013731 | AMEX60DDU001013731 |
| AMEX60DD054749 | AMEX60DD054749 |
| AMEX60DDU001031499 | AMEX60DDU001031499 |
| AMEX60DD007625 | DBR06_SOUSAS1510054[nr]\|PPP1R12A[hs] |
| AMEX60DDU001041219 | AMEX60DDU001041219 |
| AMEX60DD045171 | BN2614_LOCUS1[nr] |
| AMEX60DD056367 | ATG9A |
| AMEX60DD054186 | AMEX60DD054186 |
| AMEX60DDU001035085 | AMEX60DDU001035085 |
| AMEX60DDU001010302 | AMEX60DDU001010302 |
| AMEX60DDU001008962 | AMEX60DDU001008962 |
| AMEX60DD043771 | TRMO |
| AMEX60DDU001011921 | AMEX60DDU001011921 |
| AMEX60DD007177 | LOC113024268[nr] |
| AMEX60DD014481 | LOC107714309[nr] |
| AMEX60DD015309 | LOC107714309[nr] |
| AMEX60DD016650 | LOC107714309[nr] |
| AMEX60DD018760 | LOC107714309[nr] |
| AMEX60DDU001006637 | LOC109257579[nr]\|CLINT1[hs] |
| AMEX60DD050421 | MED27 |
| AMEX60DDU001041140 | AMEX60DDU001041140 |
| AMEX60DDU001012125 | AMEX60DDU001012125 |
| AMEX60DDU001027788 | AMEX60DDU001027788 |

| | |
|---|---|
| AMEX60DDU001017093 | LOC111559200[nr] |
| AMEX60DDU001004460 | LOC115533525[nr]\|HARBI1[hs] |
| AMEX60DD007865 | LOC115397334[nr] |
| AMEX60DD044075 | AMEX60DD044075 |
| AMEX60DDU001031369 | AMEX60DDU001031369 |
| AMEX60DD054051 | LOC115080461[nr]\|ZNF182[hs] |
| AMEX60DD036431 | RSPH9 |
| AMEX60DDU001021698 | AMEX60DDU001021698 |
| AMEX60DDU001032542 | AMEX60DDU001032542 |
| AMEX60DD035737 | AMEX60DD035737 |
| AMEX60DD011694 | EFCAB11 |
| AMEX60DDU001037766 | AMEX60DDU001037766 |
| AMEX60DD041017 | LOC114595135[nr]\|ZNF729[hs] |
| AMEX60DD008302 | DBX2 |
| AMEX60DD012533 | LOC115165874[nr]\|SPEN[hs] |
| AMEX60DDU001031315 | AMEX60DDU001031315 |
| AMEX60DDU001001029 | LOC114021760[nr] |
| AMEX60DDU001027852 | AMEX60DDU001027852 |
| AMEX60DDU001006041 | AMEX60DDU001006041 |
| AMEX60DDU001026129 | AMEX60DDU001026129 |
| AMEX60DDU001002803 | LOC107688880[nr] |
| AMEX60DD006553 | PARPI_0004754[nr]\|CRY1[hs] |
| AMEX60DD029525 | ATP5MC3[nr]\|ATP5MC2[hs] |
| AMEX60DDU001018218 | LOC108698892[nr] |
| AMEX60DDU001015706 | AMEX60DDU001015706 |
| AMEX60DDU001038755 | AMEX60DDU001038755 |
| AMEX60DDU001011726 | AMEX60DDU001011726 |
| AMEX60DD021171 | LOC100082657[nr]\|THOP1[hs] |
| AMEX60DD004984 | SVIP |
| AMEX60DD042628 | ERAP1[nr] |
| AMEX60DD052947 | SFXN2[hs] |
| AMEX60DD055333 | LOC115093846[nr]\|RAB5B[hs] |
| AMEX60DD032285 | AMEX60DD032285 |
| AMEX60DD000361 | AMEX60DD000361 |
| AMEX60DD052039 | AMEX60DD052039 |
| AMEX60DD002005 | Z043_119407[nr]\|CAB39[hs] |
| AMEX60DDU001014859 | AMEX60DDU001014859 |
| AMEX60DDU001026547 | LOC111559200[nr] |
| AMEX60DDU001009350 | AMEX60DDU001009350 |
| AMEX60DD031544 | PRDM9[nr]\|ZNF568[hs] |
| AMEX60DDU001025012 | LOC115572203[nr] |
| AMEX60DD050098 | LOC115476295[nr] |
| AMEX60DD020207 | LOC111160767[nr]\|ZNF850[hs] |
| AMEX60DDU001012294 | AMEX60DDU001012294 |
| AMEX60DD022714 | CMTM7 |

| | |
|---|---|
| AMEX60DD054705 | VPS53 |
| AMEX60DDU001010975 | VMD2[nr] |
| AMEX60DD019506 | CCT5[nr] |
| AMEX60DDU001018556 | AMEX60DDU001018556 |
| AMEX60DD013206 | LOC101389331[nr] |
| AMEX60DDU001012133 | AMEX60DDU001012133 |
| AMEX60DD036658 | AMEX60DD036658 |
| AMEX60DD006567 | TSPAN11 |
| AMEX60DD055250 | STK17B |
| AMEX60DD048790 | RBM26 |
| AMEX60DD003359 | AMEX60DD003359 |
| AMEX60DD004710 | PIK3C2A |
| AMEX60DD043869 | ABRAXAS1 |
| AMEX60DDU001000442 | AMEX60DDU001000442 |
| AMEX60DDU001040000 | AMEX60DDU001040000 |
| AMEX60DD020775 | AMEX60DD020775 |
| AMEX60DD044654 | GSTCD |
| AMEX60DD046745 | AMEX60DD046745 |
| AMEX60DDU001024413 | LOC111559200[nr] |
| AMEX60DDU001029663 | LOC115090287[nr] |
| AMEX60DDU001020645 | AMEX60DDU001020645 |
| AMEX60DD052541 | LOC108696071[nr]\|PRKG1[hs] |
| AMEX60DDU001024092 | AMEX60DDU001024092 |
| AMEX60DDU001001532 | BBIP1[nr] |
| AMEX60DDU001005312 | AMEX60DDU001005312 |
| AMEX60DDU001001457 | AMEX60DDU001001457 |
| AMEX60DD042007 | TMEM267 |
| AMEX60DDU001039411 | AMEX60DDU001039411 |
| AMEX60DD040738 | LOC108928374[nr]\|CYC1[hs] |
| AMEX60DDU001015828 | AMEX60DDU001015828 |
| AMEX60DDU001018753 | LOC115077192[nr] |
| AMEX60DD047224 | CHAF1B |
| AMEX60DDU001022840 | AMEX60DDU001022840 |
| AMEX60DD040241 | AZIN1 |
| AMEX60DD014353 | MFSD12 |
| AMEX60DDU001007245 | LOC112545658[nr] |
| AMEX60DD054877 | SLC46A1 |
| AMEX60DDU001019945 | LOC104532369[nr]\|OGDH[hs] |
| AMEX60DDU001020763 | AMEX60DDU001020763 |
| AMEX60DD024919 | AMEX60DD024919 |
| AMEX60DDU001006833 | AMEX60DDU001006833 |
| AMEX60DD037530 | AMEX60DD037530 |
| AMEX60DD030180 | PCDH12 |
| AMEX60DDU001001305 | AMEX60DDU001001305 |
| AMEX60DDU001015695 | AMEX60DDU001015695 |

| | |
|---|---|
| AMEX60DD015837 | AMEX60DD015837 |
| AMEX60DD027282 | AMEX60DD027282 |
| AMEX60DD039597 | AMEX60DD039597 |
| AMEX60DD051759 | AMEX60DD051759 |
| AMEX60DD056223 | AMEX60DD056223 |
| AMEX60DD013667 | POLRMT |
| AMEX60DDU001009093 | AMEX60DDU001009093 |
| AMEX60DD027174 | LLAP_12303[nr]\|ID1[hs] |
| AMEX60DDU001010752 | AMEX60DDU001010752 |
| AMEX60DD016601 | AMEX60DD016601 |
| AMEX60DD014012 | C8H19ORF44[nr]\|C19ORF44[hs] |
| AMEX60DDU001026857 | AMEX60DDU001026857 |
| AMEX60DDU001030485 | LOC102461666[nr] |
| AMEX60DD040019 | AMEX60DD040019 |
| AMEX60DD012399 | LOC114789697[nr]\|ZNF551[hs] |
| AMEX60DD034612 | AMEX60DD034612 |
| AMEX60DDU001030570 | AMEX60DDU001030570 |
| AMEX60DDU001033798 | AMEX60DDU001033798 |
| AMEX60DDU001032985 | AMEX60DDU001032985 |
| AMEX60DDU001015444 | AMEX60DDU001015444 |
| AMEX60DD051606 | CLDN19 |
| AMEX60DDU001038243 | EEF1AKMT1[nr] |
| AMEX60DD031152 | APOH |
| AMEX60DDU001016429 | AMEX60DDU001016429 |
| AMEX60DD045846 | RAB28 |
| AMEX60DD029377 | AMEX60DD029377 |
| AMEX60DD035330 | COG2 |
| AMEX60DD019171 | AMEX60DD019171 |
| AMEX60DD030543 | LOC109912679[nr] |
| AMEX60DD041059 | AMEX60DD041059 |
| AMEX60DDU001019357 | AMEX60DDU001019357 |
| AMEX60DD000109 | LOC103085771[nr]\|BLOC1S2[hs] |
| AMEX60DDU001029556 | AMEX60DDU001029556 |
| AMEX60DD036051 | AMEX60DD036051 |
| AMEX60DD054978 | LOC104346490[nr]\|MPP4[hs] |
| AMEX60DDU001023534 | LOC112546943[nr] |
| AMEX60DD006319 | CAV1 |
| AMEX60DDU001014710 | AMEX60DDU001014710 |
| AMEX60DDU001022067 | AMEX60DDU001022067 |
| AMEX60DD022291 | AMEX60DD022291 |
| AMEX60DD056095 | PDIA5 |
| AMEX60DDU001025915 | AMEX60DDU001025915 |
| AMEX60DDU001004319 | AMEX60DDU001004319 |
| AMEX60DD022678 | LOC109199816[nr]\|ZBED4[hs] |
| AMEX60DD026167 | NOS3 |

| | |
|---|---|
| AMEX60DDU001038203 | Y1Q_0013349[nr] |
| AMEX60DD041944 | RICTOR |
| AMEX60DD007520 | ALG10B[hs] |
| AMEX60DD052221 | AMEX60DD052221 |
| AMEX60DDU001032282 | AMEX60DDU001032282 |
| AMEX60DDU001022372 | VMD2[nr] |
| AMEX60DDU001014075 | AMEX60DDU001014075 |
| AMEX60DD044328 | METTL14[nr] |
| AMEX60DDU001041874 | AMEX60DDU001041874 |
| AMEX60DDU001010675 | AMEX60DDU001010675 |
| AMEX60DDU001018833 | AMEX60DDU001018833 |
| AMEX60DDU001007238 | AMEX60DDU001007238 |
| AMEX60DDU001013081 | AMEX60DDU001013081 |
| AMEX60DDU001041655 | AMEX60DDU001041655 |
| AMEX60DDU001007344 | N/A |
| AMEX60DD044370 | SMU1 |
| AMEX60DD038309 | SSR1 |
| AMEX60DDU001016587 | AMEX60DDU001016587 |
| AMEX60DD023206 | LOC108788235[nr] |
| AMEX60DDU001035657 | AMEX60DDU001035657 |
| AMEX60DDU001025139 | LOC100491442[nr]\|HARBI1[hs] |
| AMEX60DD023321 | DALRD3 |
| AMEX60DD026036 | CCDC12 |
| AMEX60DD050079 | TRIM3[nr]\|TRIM2[hs] |
| AMEX60DDU001003497 | AMEX60DDU001003497 |
| AMEX60DDU001000861 | AMEX60DDU001000861 |
| AMEX60DDU001020265 | PARPI_0012501[nr]\|ERV3-2[hs] |
| AMEX60DD011673 | RPS6KA5 |
| AMEX60DDU001013645 | AMEX60DDU001013645 |
| AMEX60DD046735 | AMEX60DD046735 |
| AMEX60DDU001025166 | AMEX60DDU001025166 |
| AMEX60DD044930 | AMEX60DD044930 |
| AMEX60DD027569 | CSE1L |
| AMEX60DDU001017553 | AMEX60DDU001017553 |
| AMEX60DDU001014877 | AMEX60DDU001014877 |
| AMEX60DD014128 | LOC115480220[nr] |
| AMEX60DD002998 | AMEX60DD002998 |
| AMEX60DD040715 | PPP1R16A |
| AMEX60DDU001012726 | AMEX60DDU001012726 |
| AMEX60DDU001018338 | AMEX60DDU001018338 |
| AMEX60DD024387 | AMEX60DD024387 |
| AMEX60DDU001005162 | LOC104620780[nr]\|ANKRD17[hs] |
| AMEX60DD023963 | LOC115472732[nr]\|ECM2[hs] |
| AMEX60DDU001010115 | AMEX60DDU001010115 |
| AMEX60DD047664 | AMEX60DD047664 |

| | |
| --- | --- |
| AMEX60DD019237 | N/A |
| AMEX60DD051906 | AMEX60DD051906 |
| AMEX60DD037850 | LOC115474279[nr] |
| AMEX60DDU001017742 | AMEX60DDU001017742 |
| AMEX60DDU001040603 | AMEX60DDU001040603 |
| AMEX60DDU001004862 | AMEX60DDU001004862 |
| AMEX60DD046896 | AMEX60DD046896 |
| AMEX60DDU001034952 | LOC114595149[nr] |
| AMEX60DDU001020490 | LOC107575093[nr] |
| AMEX60DDU001041112 | AMEX60DDU001041112 |
| AMEX60DD042068 | ITGA1[nr] |
| AMEX60DD019428 | LOC115472051[nr]\|CYP2J2[hs] |
| AMEX60DD048039 | C4H2ORF49[nr]\|C2ORF49[hs] |
| AMEX60DDU001000981 | D9C73_028124[nr] |
| AMEX60DDU001005669 | AMEX60DDU001005669 |
| AMEX60DDU001021726 | AMEX60DDU001021726 |
| AMEX60DD014055 | ARHGEF18 |
| AMEX60DD018908 | LOC114595149[nr] |
| AMEX60DD054888 | DR999_PMT17507[nr]\|TMEM199[hs] |
| AMEX60DDU001040260 | AMEX60DDU001040260 |
| AMEX60DDU001005297 | AMEX60DDU001005297 |
| AMEX60DDU001006652 | LOC107983103[nr] |
| AMEX60DD039930 | PI15 |
| AMEX60DD052934 | PDZD7 |
| AMEX60DD026283 | EEF2KMT |
| AMEX60DDU001023821 | AMEX60DDU001023821 |
| AMEX60DDU001000449 | AMEX60DDU001000449 |
| AMEX60DDU001013030 | NID2 |
| AMEX60DD023192 | AMEX60DD023192 |
| AMEX60DD019501 | AMEX60DD019501 |
| AMEX60DD035423 | AMEX60DD035423 |
| AMEX60DD046755 | AMEX60DD046755 |
| AMEX60DD032611 | AMEX60DD032611 |
| AMEX60DDU001030426 | AMEX60DDU001030426 |
| AMEX60DD007892 | AMEX60DD007892 |
| AMEX60DDU001027851 | AMEX60DDU001027851 |
| AMEX60DD052209 | AMEX60DD052209 |
| AMEX60DD018134 | AMEX60DD018134 |
| AMEX60DD037719 | AMEX60DD037719 |
| AMEX60DD052442 | AMEX60DD052442 |
| AMEX60DD052943 | AMEX60DD052943 |
| AMEX60DD023119 | LOC116219777[nr]\|ZNF418[hs] |
| AMEX60DD035036 | POLR1B |
| AMEX60DD052110 | AADACL4.S[nr]\|AADACL4[hs] |
| AMEX60DD054042 | AB205_0030460[nr] |

| | |
| --- | --- |
| AMEX60DDU001002057 | AMEX60DDU001002057 |
| AMEX60DD022591 | DNAJC13 |
| AMEX60DD004391 | AMEX60DD004391 |
| AMEX60DD051399 | GBF1 |
| AMEX60DDU001038156 | UY3_13263[nr] |
| AMEX60DD036445 | MRPL14 |
| AMEX60DDU001035120 | LOC108698892[nr] |
| AMEX60DDU001039257 | AMEX60DDU001039257 |
| AMEX60DDU001037451 | AMEX60DDU001037451 |
| AMEX60DDU001004176 | LOC101731199[nr]\|ZMYM5[hs] |
| AMEX60DDU001019362 | AMEX60DDU001019362 |
| AMEX60DD028051 | LOC110070806[nr]\|ZNF268[hs] |
| AMEX60DDU001041935 | AMEX60DDU001041935 |
| AMEX60DDU001003335 | AMEX60DDU001003335 |
| AMEX60DD043883 | ARHGAP24 |
| AMEX60DDU001033460 | AMEX60DDU001033460 |
| AMEX60DD009628 | AMEX60DD009628 |
| AMEX60DDU001004917 | LOC101944505[nr] |
| AMEX60DDU001001065 | E1301_TTI003913[nr] |
| AMEX60DDU001007988 | ERLEC1 |
| AMEX60DD007381 | LOC115456763[nr] |
| AMEX60DD006141 | NDUFS5 |
| AMEX60DD002817 | AMEX60DD002817 |
| AMEX60DDU001013597 | LOC111837892[nr] |
| AMEX60DDU001031503 | AMEX60DDU001031503 |
| AMEX60DDU001038186 | AMEX60DDU001038186 |
| AMEX60DDU001039291 | AMEX60DDU001039291 |
| AMEX60DD029295 | MAFF[nr]\|MAFK[hs] |
| AMEX60DDU001004911 | AMEX60DDU001004911 |
| AMEX60DDU001039394 | AMEX60DDU001039394 |
| AMEX60DD015728 | USP21 |
| AMEX60DDU001031079 | LOC104942223[nr] |
| AMEX60DDU001036362 | AMEX60DDU001036362 |
| AMEX60DDU001018365 | LOC115084588[nr] |
| AMEX60DD040438 | FBXO32 |
| AMEX60DD046738 | POGLUT1[nr] |
| AMEX60DD005832 | UTP11 |
| AMEX60DDU001005931 | AMEX60DDU001005931 |
| AMEX60DDU001021717 | LOC112547415[nr] |
| AMEX60DDU001041331 | AMEX60DDU001041331 |
| AMEX60DD026288 | LOC107385925[nr] |
| AMEX60DD024436 | WRN |
| AMEX60DDU001037650 | AMEX60DDU001037650 |
| AMEX60DD000244 | PARPI_0011654[nr] |
| AMEX60DD020661 | AMEX60DD020661 |

| | |
|---|---|
| AMEX60DDU001040934 | AMEX60DDU001040934 |
| AMEX60DDU001021158 | AMEX60DDU001021158 |
| AMEX60DDU001024760 | AMEX60DDU001024760 |
| AMEX60DDU001005085 | AMEX60DDU001005085 |
| AMEX60DDU001026244 | AMEX60DDU001026244 |
| AMEX60DD054347 | AMEX60DD054347 |
| AMEX60DDU001029147 | D4764_06G0008140[nr] |
| AMEX60DD030483 | MRTFA |
| AMEX60DD018983 | PIGK |
| AMEX60DDU001038827 | LOC105936946[nr]\|ENV[hs] |
| AMEX60DD012211 | EGLN3[nr] |
| AMEX60DDU001035473 | PARPI_0009853[nr] |
| AMEX60DD003726 | GLDN |
| AMEX60DDU001041161 | AMEX60DDU001041161 |
| AMEX60DD050345 | PTGES[nr] |
| AMEX60DD044207 | LOC115089273[nr] |
| AMEX60DD004305 | NAP1L4 |
| AMEX60DD051078 | SMAX5B_007995[nr]\|TUBB4B[hs] |
| AMEX60DD005435 | ZCCHC17 |
| AMEX60DDU001033147 | AMEX60DDU001033147 |
| AMEX60DD041310 | AMEX60DD041310 |
| AMEX60DDU001023372 | D4764_16G0000910[nr]\|ENV[hs] |
| AMEX60DD027544 | AMEX60DD027544 |
| AMEX60DDU001002485 | AMEX60DDU001002485 |
| AMEX60DDU001014669 | AMEX60DDU001014669 |
| AMEX60DDU001034910 | LOC112547415[nr] |
| AMEX60DDU001011773 | AMEX60DDU001011773 |
| AMEX60DD026824 | AMEX60DD026824 |
| AMEX60DDU001027240 | AMEX60DDU001027240 |
| AMEX60DD050297 | PKN3[nr]\|PKN2[hs] |
| AMEX60DDU001011848 | AMEX60DDU001011848 |
| AMEX60DD048257 | LOC108708418[nr]\|CFAP97D2[hs] |
| AMEX60DD012525 | AMEX60DD012525 |
| AMEX60DDU001014107 | AMEX60DDU001014107 |
| AMEX60DDU001004151 | TSC22D2 |
| AMEX60DDU001013807 | AMEX60DDU001013807 |
| AMEX60DD001366 | DBNL |
| AMEX60DDU001039594 | AMEX60DDU001039594 |
| AMEX60DD027978 | ITGAL |
| AMEX60DD012966 | LOC111606693[nr] |
| AMEX60DDU001010587 | ZNF432[nr]\|PRDM9[hs] |
| AMEX60DD047131 | AMEX60DD047131 |
| AMEX60DD038948 | ZNF830 |
| AMEX60DD002027 | ATP1B3.L[nr]\|ATP1B3[hs] |
| AMEX60DD045303 | HPGD |

| | |
|---|---|
| AMEX60DD032675 | DGUOK |
| AMEX60DDU001020853 | AMEX60DDU001020853 |
| AMEX60DDU001021288 | AMEX60DDU001021288 |
| AMEX60DDU001022197 | AMEX60DDU001022197 |
| AMEX60DD025301 | LOC111850681[nr] |
| AMEX60DDU001007240 | AMEX60DDU001007240 |
| AMEX60DD010461 | AMEX60DD010461 |
| AMEX60DDU001028637 | AMEX60DDU001028637 |
| AMEX60DDU001029329 | AMEX60DDU001029329 |
| AMEX60DD055844 | MONAX_5E005502[nr]\|GALNT13[hs] |
| AMEX60DDU001020559 | AMEX60DDU001020559 |
| AMEX60DD055705 | HNRNPA1[nr] |
| AMEX60DDU001025702 | AMEX60DDU001025702 |
| AMEX60DD029078 | SERHL2 |
| AMEX60DDU001002966 | AMEX60DDU001002966 |
| AMEX60DDU001019467 | AMEX60DDU001019467 |
| AMEX60DD037003 | STARD8[nr]\|STARD13[hs] |
| AMEX60DDU001017281 | AMEX60DDU001017281 |
| AMEX60DD019853 | AMEX60DD019853 |
| AMEX60DD027982 | AMEX60DD027982 |
| AMEX60DD005368 | AMEX60DD005368 |
| AMEX60DDU001000694 | AMEX60DDU001000694 |
| AMEX60DD009535 | LOC115474853[nr] |
| AMEX60DDU001009905 | PRKAR2A[hs] |
| AMEX60DDU001013061 | AMEX60DDU001013061 |
| AMEX60DD005987 | LOC115134013[nr] |
| AMEX60DDU001000576 | AMEX60DDU001000576 |
| AMEX60DDU001009802 | LOC112842401[nr]\|ENV[hs] |
| AMEX60DDU001017020 | AMEX60DDU001017020 |
| AMEX60DD028538 | AMEX60DD028538 |
| AMEX60DD012351 | LOC115080625[nr]\|ZNF777[hs] |
| AMEX60DD050275 | LOC115370421[nr] |
| AMEX60DDU001040250 | LOC107983321[nr] |
| AMEX60DD047828 | REV1 |
| AMEX60DD005220 | AMEX60DD005220 |
| AMEX60DD038772 | AMEX60DD038772 |
| AMEX60DDU001032096 | AMEX60DDU001032096 |
| AMEX60DD050782 | MRRF |
| AMEX60DD041961 | PRKAA1 |
| AMEX60DDU001022178 | AMEX60DDU001022178 |
| AMEX60DD017376 | PITPNC1[hs] |
| AMEX60DD047299 | AMEX60DD047299 |
| AMEX60DDU001029291 | AMEX60DDU001029291 |
| AMEX60DD015788 | AMEX60DD015788 |
| AMEX60DD016450 | AMEX60DD016450 |

| | |
| --- | --- |
| AMEX60DD022609 | AMEX60DD022609 |
| AMEX60DDU001038936 | AMEX60DDU001038936 |
| AMEX60DDU001008713 | AMEX60DDU001008713 |
| AMEX60DD037156 | AMEX60DD037156 |
| AMEX60DD041978 | UY3_12585[nr]\|PLCXD3[hs] |
| AMEX60DDU001015738 | AMEX60DDU001015738 |
| AMEX60DDU001001150 | D4764_20G0003880[nr] |
| AMEX60DDU001037787 | AMEX60DDU001037787 |
| AMEX60DD007453 | NAMPT.S[nr] |
| AMEX60DDU001022702 | AMEX60DDU001022702 |
| AMEX60DD007676 | SLC6A15 |
| AMEX60DD002288 | CEP19 |
| AMEX60DDU001005331 | SMC3 |
| AMEX60DD023532 | LOC103544384[nr] |
| AMEX60DDU001022907 | AMEX60DDU001022907 |
| AMEX60DD019452 | LOC115472412[nr] |
| AMEX60DDU001022464 | AMEX60DDU001022464 |
| AMEX60DD013439 | ALOX12[nr]\|ALOX5[hs] |
| AMEX60DD012102 | DCAF5 |
| AMEX60DD005606 | CD164L2 |
| AMEX60DDU001037388 | AMEX60DDU001037388 |
| AMEX60DD014920 | SELENBP1 |
| AMEX60DD037785 | N/A |
| AMEX60DDU001008633 | AMEX60DDU001008633 |
| AMEX60DD043925 | NANS |
| AMEX60DDU001027457 | AMEX60DDU001027457 |
| AMEX60DDU001033323 | LOC102461666[nr] |
| AMEX60DDU001036357 | AMEX60DDU001036357 |
| AMEX60DDU001002557 | LOC114595149[nr] |
| AMEX60DDU001007495 | TMEM231 |
| AMEX60DDU001022919 | AMEX60DDU001022919 |
| AMEX60DDU001004206 | AMEX60DDU001004206 |
| AMEX60DDU001018582 | AMEX60DDU001018582 |
| AMEX60DD012233 | RALGAPA1 |
| AMEX60DD012554 | LYPA_23C019876[nr]\|SPEN[hs] |
| AMEX60DDU001036200 | AMEX60DDU001036200 |
| AMEX60DDU001006845 | GSONMT00045911001[nr] |
| AMEX60DDU001021239 | AMEX60DDU001021239 |
| AMEX60DD031626 | LOC115080680[nr]\|KRT15[hs] |
| AMEX60DD042862 | SNCAIP |
| AMEX60DDU001032989 | AMEX60DDU001032989 |
| AMEX60DD010502 | NFKBIL1 |
| AMEX60DD055310 | MAIP1 |
| AMEX60DD002571 | BAG4 |
| AMEX60DD052292 | FUOM |

| | |
|---|---|
| AMEX60DD032944 | ADGRF3[hs] |
| AMEX60DDU001017745 | LOC109100802[nr] |
| AMEX60DDU001007787 | VMD2[nr] |
| AMEX60DD034372 | AMEX60DD034372 |
| AMEX60DDU001016594 | AMEX60DDU001016594 |
| AMEX60DDU001027861 | AMEX60DDU001027861 |
| AMEX60DDU001021041 | LOC115472519[nr] |
| AMEX60DD002580 | NSD3 |
| AMEX60DDU001013553 | AMEX60DDU001013553 |
| AMEX60DD053353 | BUB3.L[nr]\|BUB3[hs] |
| AMEX60DDU001022095 | LOC115084588[nr] |
| AMEX60DDU001002164 | POLA1[hs] |
| AMEX60DD022601 | MRPL3 |
| AMEX60DD049565 | GPR83.2.L[nr]\|GPR83[hs] |
| AMEX60DD012409 | LOC115083636[nr]\|ZNF729[hs] |
| AMEX60DD039268 | RNMT |
| AMEX60DDU001000673 | AMEX60DDU001000673 |
| AMEX60DDU001001101 | AMEX60DDU001001101 |
| AMEX60DD047766 | CYFIP1 |
| AMEX60DDU001033434 | AMEX60DDU001033434 |
| AMEX60DDU001023448 | AMEX60DDU001023448 |
| AMEX60DDU001006317 | AMEX60DDU001006317 |
| AMEX60DD050686 | PDZD11 |
| AMEX60DD023697 | BICD2 |
| AMEX60DDU001028887 | AMEX60DDU001028887 |
| AMEX60DDU001031449 | AAES_154063[nr]\|RALYL[hs] |
| AMEX60DDU001006829 | AMEX60DDU001006829 |
| AMEX60DD049480 | DYNC2H1 |
| AMEX60DDU001041358 | AMEX60DDU001041358 |
| AMEX60DD004837 | AMEX60DD004837 |
| AMEX60DD007777 | CKAP4 |
| AMEX60DD045959 | LOC104376928[nr]\|SORCS2[hs] |
| AMEX60DD029185 | XRCC6 |
| AMEX60DD030388 | LCP2 |
| AMEX60DD039922 | TMEM70 |
| AMEX60DD043903 | EIF4E[nr] |
| AMEX60DDU001041541 | AMEX60DDU001041541 |
| AMEX60DD030359 | AMEX60DD030359 |
| AMEX60DDU001018616 | LOC112547415[nr] |
| AMEX60DDU001034065 | AMEX60DDU001034065 |
| AMEX60DD006273 | TUBGCP6[nr] |
| AMEX60DDU001012814 | LOC115575973[nr] |
| AMEX60DD040239 | AMEX60DD040239 |
| AMEX60DDU001016071 | LOC115422500[nr]\|HARBI1[hs] |
| AMEX60DDU001026268 | AMEX60DDU001026268 |

| | |
| --- | --- |
| AMEX60DD021274 | N333_04551[nr]\|MAP3K2[hs] |
| AMEX60DDU001027118 | AMEX60DDU001027118 |
| AMEX60DD001452 | BNIP3L |
| AMEX60DD029042 | LOC115079775[nr]\|ANKHD1[hs] |
| AMEX60DD031709 | AMEX60DD031709 |
| AMEX60DDU001041097 | AMEX60DDU001041097 |
| AMEX60DD009198 | AMEX60DD009198 |
| AMEX60DDU001017008 | AMEX60DDU001017008 |
| AMEX60DD052783 | LYPA_23C021455[nr]\|ATP6V0E2[hs] |
| AMEX60DD019798 | AMEX60DD019798 |
| AMEX60DDU001018376 | AMEX60DDU001018376 |
| AMEX60DD023329 | ARIH2 |
| AMEX60DDU001023557 | AMEX60DDU001023557 |
| AMEX60DDU001031367 | CTNND1[nr] |
| AMEX60DD016835 | AMEX60DD016835 |
| AMEX60DD024189 | AMEX60DD024189 |
| AMEX60DD039858 | EOD39_17035[nr] |
| AMEX60DDU001007933 | AMEX60DDU001007933 |
| AMEX60DD044466 | LOC115098599[nr] |
| AMEX60DD016267 | LOC115080120[nr]\|TSPAN4[hs] |
| AMEX60DD034608 | LOC104491737[nr]\|LYST[hs] |
| AMEX60DD041064 | AMEX60DD041064 |
| AMEX60DD007019 | AMEX60DD007019 |
| AMEX60DDU001005424 | AMEX60DDU001005424 |
| AMEX60DDU001007563 | AMEX60DDU001007563 |
| AMEX60DDU001017500 | AMEX60DDU001017500 |
| AMEX60DDU001022389 | AMEX60DDU001022389 |
| AMEX60DD055014 | ABI2 |
| AMEX60DDU001004029 | AMEX60DDU001004029 |
| AMEX60DD052070 | C1QB |
| AMEX60DD013414 | AMEX60DD013414 |
| AMEX60DDU001023717 | AMEX60DDU001023717 |
| AMEX60DDU001039578 | AMEX60DDU001039578 |
| AMEX60DDU001013160 | AMEX60DDU001013160 |
| AMEX60DD056218 | MGAT4B |
| AMEX60DDU001007994 | AMEX60DDU001007994 |
| AMEX60DDU001023014 | AMEX60DDU001023014 |
| AMEX60DDU001038056 | AMEX60DDU001038056 |
| AMEX60DDU001012901 | AMEX60DDU001012901 |
| AMEX60DDU001032528 | AMEX60DDU001032528 |
| AMEX60DDU001024705 | LOC106731654[nr] |
| AMEX60DDU001034931 | AMEX60DDU001034931 |
| AMEX60DD030277 | TMCO6 |
| AMEX60DDU001004465 | AMEX60DDU001004465 |
| AMEX60DDU001022566 | AMEX60DDU001022566 |

| | |
| --- | --- |
| AMEX60DD000143 | AMEX60DD000143 |
| AMEX60DD034819 | LOC115776869[nr]\|ZBED5[hs] |
| AMEX60DD046693 | NPM1[nr] |
| AMEX60DDU001024601 | AMEX60DDU001024601 |
| AMEX60DD008719 | CGPICR_004007[nr]\|TMEM167B[hs] |
| AMEX60DD027227 | LOC103346740[nr]\|NDUFV3[hs] |
| AMEX60DD028579 | DR999_PMT21268[nr] |
| AMEX60DDU001017982 | UY3_10192[nr] |
| AMEX60DD000198 | FBRSL1 |
| AMEX60DDU001001581 | AMEX60DDU001001581 |
| AMEX60DD008199 | DYRK2 |
| AMEX60DD025507 | AMEX60DD025507 |
| AMEX60DDU001003378 | AMEX60DDU001003378 |
| AMEX60DDU001016822 | AMEX60DDU001016822 |
| AMEX60DD055214 | LOC116043362[nr] |
| AMEX60DD037847 | AMEX60DD037847 |
| AMEX60DDU001031604 | LRRC31 |
| AMEX60DDU001038189 | AMEX60DDU001038189 |
| AMEX60DD039697 | RB1CC1 |
| AMEX60DDU001041298 | AMEX60DDU001041298 |
| AMEX60DDU001007976 | LOC108716592[nr] |
| AMEX60DDU001003930 | AMEX60DDU001003930 |
| AMEX60DDU001009664 | AMEX60DDU001009664 |
| AMEX60DDU001011622 | PARPI_0022647[nr] |
| AMEX60DDU001007541 | UY3_10192[nr]\|KIAA1702[hs] |
| AMEX60DD013911 | CCDC194[nr] |
| AMEX60DDU001024140 | AMEX60DDU001024140 |
| AMEX60DD033381 | AMEX60DD033381 |
| AMEX60DDU001040428 | LOC102461666[nr] |
| AMEX60DD022872 | AMEX60DD022872 |
| AMEX60DDU001020571 | AMEX60DDU001020571 |
| AMEX60DD028318 | LOC115094173[nr]\|NLK[hs] |
| AMEX60DDU001029391 | AMEX60DDU001029391 |
| AMEX60DD041049 | CR1-3[nr] |
| AMEX60DD003103 | LOC115478596[nr]\|PTPRH[hs] |
| AMEX60DD021129 | LOC112157476[nr]\|ZBED9[hs] |
| AMEX60DDU001024680 | AMEX60DDU001024680 |
| AMEX60DD054070 | LOC115159828[nr] |
| AMEX60DDU001040864 | AMEX60DDU001040864 |
| AMEX60DD018398 | PBX1 |
| AMEX60DDU001011206 | AMEX60DDU001011206 |
| AMEX60DDU001009653 | AMEX60DDU001009653 |
| AMEX60DD006358 | AMEX60DD006358 |
| AMEX60DD034458 | HINT1[nr] |
| AMEX60DDU001000125 | LOC102461666[nr] |

| | |
| --- | --- |
| AMEX60DD009610 | LOC115077580[nr] |
| AMEX60DDU001012851 | AMEX60DDU001012851 |
| AMEX60DDU001039317 | AMEX60DDU001039317 |
| AMEX60DDU001006297 | AMEX60DDU001006297 |
| AMEX60DD043167 | CZH9ORF85[nr]\|C9ORF85[hs] |
| AMEX60DDU001006362 | AMEX60DDU001006362 |
| AMEX60DDU001006294 | LOC114595149[nr] |
| AMEX60DD015408 | PSME3IP1 |
| AMEX60DDU001002787 | AMEX60DDU001002787 |
| AMEX60DD050765 | ZBED9[hs] |
| AMEX60DDU001002062 | AMEX60DDU001002062 |
| AMEX60DDU001010195 | AMEX60DDU001010195 |
| AMEX60DDU001008537 | PTTG1 |
| AMEX60DDU001027414 | AMEX60DDU001027414 |
| AMEX60DDU001008468 | LOC101942723[nr] |
| AMEX60DDU001003546 | AMEX60DDU001003546 |
| AMEX60DDU001028426 | CABP1 |
| AMEX60DD032903 | LOC115088121[nr] |
| AMEX60DDU001001609 | AMEX60DDU001001609 |
| AMEX60DDU001039961 | AMEX60DDU001039961 |
| AMEX60DD037486 | MONAX_5E040606[nr]\|GPC3[hs] |
| AMEX60DD027045 | RGS19 |
| AMEX60DDU001020822 | LOC115395558[nr] |
| AMEX60DD031500 | LOC115809849[nr] |
| AMEX60DDU001021027 | AMEX60DDU001021027 |
| AMEX60DDU001007115 | AMEX60DDU001007115 |
| AMEX60DDU001041427 | AMEX60DDU001041427 |
| AMEX60DDU001001308 | PARPI_0021354[nr] |
| AMEX60DDU001035131 | AMEX60DDU001035131 |
| AMEX60DD000787 | AMEX60DD000787 |
| AMEX60DD039834 | N/A |
| AMEX60DDU001015067 | AMEX60DDU001015067 |
| AMEX60DD012981 | AMEX60DD012981 |
| AMEX60DD038981 | SCGN |
| AMEX60DDU001018081 | LOC112543511[nr] |
| AMEX60DDU001039880 | AMEX60DDU001039880 |
| AMEX60DD039896 | TRPA1 |
| AMEX60DDU001014659 | AMEX60DDU001014659 |
| AMEX60DDU001041799 | AMEX60DDU001041799 |
| AMEX60DDU001031564 | AMEX60DDU001031564 |
| AMEX60DD054241 | VPS37D |
| AMEX60DD055959 | UBXN4.L[nr]\|UBXN4[hs] |
| AMEX60DD007845 | NUAK1 |
| AMEX60DDU001002535 | AMEX60DDU001002535 |
| AMEX60DD005291 | LOC104035565[nr]\|C11ORF49[hs] |

| | |
|---|---|
| AMEX60DD042257 | SREK1 |
| AMEX60DD006347 | GXYLT1 |
| AMEX60DD031329 | NDUFAF8[nr] |
| AMEX60DDU001026814 | AMEX60DDU001026814 |
| AMEX60DD019094 | ZNF326 |
| AMEX60DD027346 | RTF2[nr] |
| AMEX60DDU001020174 | AMEX60DDU001020174 |
| AMEX60DDU001008931 | LOC112843956[nr] |
| AMEX60DD005218 | HYTOHE[nr]\|TLL2[hs] |
| AMEX60DD009252 | RBM15[nr] |
| AMEX60DDU001018751 | LOC108709060[nr]\|LOC340211[hs] |
| AMEX60DD025929 | SMCR8 |
| AMEX60DDU001015172 | LOC112545447[nr] |
| AMEX60DD037035 | AMEX60DD037035 |
| AMEX60DD024266 | ACTN4 |
| AMEX60DD012365 | LOC115642921[nr]\|ZNF662[hs] |
| AMEX60DD014203 | AMEX60DD014203 |
| AMEX60DD020650 | AMEX60DD020650 |
| AMEX60DD021964 | TAX1BP1 |
| AMEX60DDU001033967 | AMEX60DDU001033967 |
| AMEX60DDU001040041 | AMEX60DDU001040041 |
| AMEX60DD010349 | AMEX60DD010349 |
| AMEX60DD036362 | AMEX60DD036362 |
| AMEX60DD031198 | AMEX60DD031198 |
| AMEX60DD055540 | COL6A1 |
| AMEX60DD031860 | DNMT1 |
| AMEX60DDU001032593 | AMEX60DDU001032593 |
| AMEX60DD020902 | TNRC6A |
| AMEX60DD003373 | AMEX60DD003373 |
| AMEX60DD013520 | LOC115097464[nr] |
| AMEX60DDU001019524 | AMEX60DDU001019524 |
| AMEX60DD027589 | NCOA3 |
| AMEX60DD023364 | AMEX60DD023364 |
| AMEX60DDU001010684 | AMEX60DDU001010684 |
| AMEX60DDU001040739 | AMEX60DDU001040739 |
| AMEX60DDU001036556 | AMEX60DDU001036556 |
| AMEX60DD028010 | AMEX60DD028010 |
| AMEX60DD009841 | LOC111946802[nr] |
| AMEX60DDU001007623 | AMEX60DDU001007623 |
| AMEX60DDU001029015 | LOC115088534[nr]\|HARBI1[hs] |
| AMEX60DD045648 | N4BP2[nr] |
| AMEX60DD036621 | PRDM9[nr]\|LOC90346[hs] |
| AMEX60DDU001040115 | AMEX60DDU001040115 |
| AMEX60DDU001041195 | AMEX60DDU001041195 |
| AMEX60DD034850 | MAP3K5 |

| | |
|---|---|
| AMEX60DDU001019200 | AMEX60DDU001019200 |
| AMEX60DDU001029379 | AMEX60DDU001029379 |
| AMEX60DD009639 | AMEX60DD009639 |
| AMEX60DD009640 | AMEX60DD009640 |
| AMEX60DDU001026290 | DENND4B |
| AMEX60DD023036 | PRDM9[nr]\|ZNF84[hs] |
| AMEX60DD011435 | LOC107374453[nr]\|LOC100130764[hs] |
| AMEX60DD025405 | UY3_04270[nr] |
| AMEX60DDU001012481 | PARPI_0025686[nr] |
| AMEX60DD054221 | LOC115097956[nr]\|CCL3L1[hs] |
| AMEX60DD010997 | LOC115083636[nr]\|ZNF850[hs] |
| AMEX60DD010823 | HSD17B8 |
| AMEX60DDU001023044 | AMEX60DDU001023044 |
| AMEX60DDU001016146 | AMEX60DDU001016146 |
| AMEX60DDU001001604 | AMEX60DDU001001604 |
| AMEX60DDU001025474 | AMEX60DDU001025474 |
| AMEX60DDU001042236 | AMEX60DDU001042236 |
| AMEX60DD046737 | VANGL1[nr] |
| AMEX60DDU001039293 | AMEX60DDU001039293 |
| AMEX60DDU001008780 | LOC112543511[nr] |
| AMEX60DDU001037925 | AMEX60DDU001037925 |
| AMEX60DDU001014030 | AMEX60DDU001014030 |
| AMEX60DD012593 | SPEN[nr] |
| AMEX60DDU001010950 | LOC112547415[nr] |
| AMEX60DD050767 | ZBTB26[nr] |
| AMEX60DD035333 | AGT |
| AMEX60DDU001023219 | AMEX60DDU001023219 |
| AMEX60DD019537 | SSBP3 |
| AMEX60DDU001012600 | LOC108797154[nr] |
| AMEX60DDU001033844 | AMEX60DDU001033844 |
| AMEX60DDU001009576 | GLA |
| AMEX60DDU001041861 | AMEX60DDU001041861 |
| AMEX60DD039058 | AMEX60DD039058 |
| AMEX60DD013482 | AMEX60DD013482 |
| AMEX60DD043550 | REST |
| AMEX60DD054301 | TPST1 |
| AMEX60DD024902 | AMEX60DD024902 |
| AMEX60DD013975 | SUGP2 |
| AMEX60DDU001017076 | AMEX60DDU001017076 |
| AMEX60DD003150 | TCTEX1D2 |
| AMEX60DD031852 | AMEX60DD031852 |
| AMEX60DD053191 | ABLIM1 |
| AMEX60DDU001017083 | AMEX60DDU001017083 |
| AMEX60DDU001013461 | AMEX60DDU001013461 |
| AMEX60DDU001014136 | AMEX60DDU001014136 |

| | |
| --- | --- |
| AMEX60DD039528 | AMEX60DD039528 |
| AMEX60DD045093 | AMEX60DD045093 |
| AMEX60DDU001020313 | AMEX60DDU001020313 |
| AMEX60DD021420 | AMEX60DD021420 |
| AMEX60DD031114 | CUNH17ORF58[nr]\|C17ORF58[hs] |
| AMEX60DDU001020364 | LOC107121716[nr] |
| AMEX60DD016919 | ATP1A2[hs] |
| AMEX60DDU001030944 | AMEX60DDU001030944 |
| AMEX60DDU001017549 | LOC115424882[nr] |
| AMEX60DD015084 | AMEX60DD015084 |
| AMEX60DD034070 | AMEX60DD034070 |
| AMEX60DD012610 | LOC115077920[nr]\|PCOLCE[hs] |
| AMEX60DDU001008722 | MONAX_5E006964[nr]\|KLHL12[hs] |
| AMEX60DD016964 | AMEX60DD016964 |
| AMEX60DDU001021313 | AMEX60DDU001021313 |
| AMEX60DDU001015702 | AMEX60DDU001015702 |
| AMEX60DD040133 | LOC113837993[nr] |
| AMEX60DDU001012578 | AMEX60DDU001012578 |
| AMEX60DD032566 | LOC107716958[nr]\|UCKL1[hs] |
| AMEX60DD013809 | ROHU_036853[nr] |
| AMEX60DD016599 | AMEX60DD016599 |
| AMEX60DDU001038605 | AMEX60DDU001038605 |
| AMEX60DDU001004332 | AMEX60DDU001004332 |
| AMEX60DD020234 | LOC115361035[nr] |
| AMEX60DD049028 | AMEX60DD049028 |
| AMEX60DD003866 | SENP8 |
| AMEX60DDU001040298 | AMEX60DDU001040298 |
| AMEX60DD034157 | PLN[nr] |
| AMEX60DDU001030474 | AMEX60DDU001030474 |
| AMEX60DDU001019049 | AMEX60DDU001019049 |
| AMEX60DDU001037223 | LOC111559200[nr] |
| AMEX60DD019177 | CLCC1 |
| AMEX60DD051842 | LOC113843936[nr]\|ZSWIM8[hs] |
| AMEX60DDU001026912 | AMEX60DDU001026912 |
| AMEX60DDU001028906 | AMEX60DDU001028906 |
| AMEX60DDU001031220 | FD754_022392[nr]\|PEG10[hs] |
| AMEX60DD035498 | ARFGEF3 |
| AMEX60DD006426 | MCAT[nr] |
| AMEX60DD009713 | LOC112543511[nr] |
| AMEX60DDU001025746 | AMEX60DDU001025746 |
| AMEX60DD054897 | LOC116280854[nr] |
| AMEX60DD053881 | AMEX60DD053881 |
| AMEX60DD053882 | AMEX60DD053882 |
| AMEX60DDU001034070 | AMEX60DDU001034070 |
| AMEX60DD001209 | STARD7 |

| | |
|---|---|
| AMEX60DDU001016798 | AMEX60DDU001016798 |
| AMEX60DDU001031232 | AMEX60DDU001031232 |
| AMEX60DDU001004559 | AMEX60DDU001004559 |
| AMEX60DDU001001731 | LOC115396492[nr] |
| AMEX60DDU001033427 | LOC103769663[nr]\|FLJ45337[hs] |
| AMEX60DD026937 | RPS21 |
| AMEX60DD012130 | LOC114552212[nr] |
| AMEX60DDU001026437 | AMEX60DDU001026437 |
| AMEX60DDU001022844 | AMEX60DDU001022844 |
| AMEX60DDU001033255 | AMEX60DDU001033255 |
| AMEX60DDU001033920 | AMEX60DDU001033920 |
| AMEX60DDU001007861 | AMEX60DDU001007861 |
| AMEX60DDU001034943 | LOC106706602[nr] |
| AMEX60DDU001040031 | AMEX60DDU001040031 |
| AMEX60DDU001040875 | K8[nr]\|KRT8[hs] |
| AMEX60DD041744 | ACAA2 |
| AMEX60DDU001039056 | LOC106702273[nr] |
| AMEX60DD030281 | SLC35A4 |
| AMEX60DD052204 | ZNF503 |
| AMEX60DDU001013973 | RAD51D |
| AMEX60DD022050 | AMEX60DD022050 |
| AMEX60DDU001024562 | AMEX60DDU001024562 |
| AMEX60DD048190 | TM9SF2 |
| AMEX60DD002216 | SNED1.L[nr]\|SNED1[hs] |
| AMEX60DDU001024880 | AMEX60DDU001024880 |
| AMEX60DDU001011248 | AMEX60DDU001011248 |
| AMEX60DDU001036297 | AMEX60DDU001036297 |
| AMEX60DD035853 | ASB3 |
| AMEX60DD021921 | AMEX60DD021921 |
| AMEX60DDU001024322 | AMEX60DDU001024322 |
| AMEX60DDU001012581 | AMEX60DDU001012581 |
| AMEX60DDU001022187 | AMEX60DDU001022187 |
| AMEX60DD017116 | AMEX60DD017116 |
| AMEX60DD010778 | ZBTB9 |
| AMEX60DDU001012844 | VMD2[nr] |
| AMEX60DDU001041092 | AMEX60DDU001041092 |
| AMEX60DD040847 | LOC114595135[nr]\|ZNF347[hs] |
| AMEX60DDU001007419 | AMEX60DDU001007419 |
| AMEX60DD027872 | PDLIM7.S[nr]\|PDLIM7[hs] |
| AMEX60DDU001021426 | PARPI_0033309[nr] |
| AMEX60DD049342 | ZDHHC20 |
| AMEX60DD014405 | LOC112531384[nr] |
| AMEX60DD031457 | TMC8 |
| AMEX60DDU001008089 | AMEX60DDU001008089 |
| AMEX60DDU001008522 | DNTS_016476[nr] |

| | |
| --- | --- |
| AMEX60DD010057 | KAT2A |
| AMEX60DDU001041946 | Y1Q_0016857[nr] |
| AMEX60DD003617 | BLOC1S6 |
| AMEX60DD051496 | HP1BP3 |
| AMEX60DDU001036207 | AMEX60DDU001036207 |
| AMEX60DD001022 | LOC113837993[nr] |
| AMEX60DDU001025264 | AMEX60DDU001025264 |
| AMEX60DD044802 | LOC115478329[nr] |
| AMEX60DDU001018109 | LOC108493064[nr] |
| AMEX60DD049516 | RPL8 |
| AMEX60DDU001021173 | LOC103278924[nr] |
| AMEX60DDU001023982 | LOC103278924[nr] |
| AMEX60DD008887 | AMEX60DD008887 |
| AMEX60DDU001018184 | LOC112843289[nr] |
| AMEX60DD037630 | AMEX60DD037630 |
| AMEX60DD020805 | RPL3L[nr] |
| AMEX60DDU001003965 | AMEX60DDU001003965 |
| AMEX60DD014625 | LOC115078786[nr]\|CRP[hs] |
| AMEX60DD035316 | AMEX60DD035316 |
| AMEX60DD021540 | NPRL3 |
| AMEX60DD042238 | NLN[nr] |
| AMEX60DD039975 | MRPS28 |
| AMEX60DD024554 | EGLN2 |
| AMEX60DD004218 | DIS3L |
| AMEX60DD030059 | MRPL22[nr] |
| AMEX60DDU001015551 | TRANK1 |
| AMEX60DD047505 | GBE1 |
| AMEX60DDU001013736 | AMEX60DDU001013736 |
| AMEX60DDU001021296 | AMEX60DDU001021296 |
| AMEX60DDU001023603 | UY3_00081[nr] |
| AMEX60DD011941 | LOC115090047[nr]\|ACOT4[hs] |
| AMEX60DDU001033425 | DUI87_35001[nr]\|ZKSCAN3[hs] |
| AMEX60DDU001037040 | AMEX60DDU001037040 |
| AMEX60DD007493 | AMEX60DD007493 |
| AMEX60DDU001006132 | AMEX60DDU001006132 |
| AMEX60DD052981 | ARL3 |
| AMEX60DDU001031097 | AMEX60DDU001031097 |
| AMEX60DD022307 | SNX13 |
| AMEX60DD007290 | TCIRG1 |
| AMEX60DDU001034653 | PARPI_0028727[nr] |
| AMEX60DD051761 | AMEX60DD051761 |
| AMEX60DD055887 | AMEX60DD055887 |
| AMEX60DDU001029531 | AMEX60DDU001029531 |
| AMEX60DDU001026976 | AMEX60DDU001026976 |
| AMEX60DDU001018836 | AMEX60DDU001018836 |

| | |
|---|---|
| AMEX60DD041533 | AMEX60DD041533 |
| AMEX60DD006234 | LOC104542780[nr]\|CACNA2D1[hs] |
| AMEX60DDU001029346 | AMEX60DDU001029346 |
| AMEX60DDU001015734 | LOC102361187[nr] |
| AMEX60DD043267 | AMEX60DD043267 |
| AMEX60DDU001035459 | AMEX60DDU001035459 |
| AMEX60DD047155 | N/A |
| AMEX60DD047467 | N/A |
| AMEX60DDU001029054 | AMEX60DDU001029054 |
| AMEX60DDU001009136 | AMEX60DDU001009136 |
| AMEX60DD030127 | SYNPO |
| AMEX60DDU001031856 | IP6K3[nr] |
| AMEX60DDU001008369 | XELAEV_18046840MG[nr] |
| AMEX60DD011317 | LOC102206432[nr]\|CYP46A1[hs] |
| AMEX60DD054398 | LOC115572404[nr] |
| AMEX60DDU001016259 | ROHU_011646[nr] |
| AMEX60DD039522 | OSBPL1A |
| AMEX60DDU001006592 | LOC107392026[nr]\|C17ORF113[hs] |
| AMEX60DDU001019987 | AMEX60DDU001019987 |
| AMEX60DDU001027566 | AMEX60DDU001027566 |
| AMEX60DDU001013891 | AMEX60DDU001013891 |
| AMEX60DD025687 | AMEX60DD025687 |
| AMEX60DD022878 | AMEX60DD022878 |
| AMEX60DDU001016552 | AMEX60DDU001016552 |
| AMEX60DDU001020886 | AMEX60DDU001020886 |
| AMEX60DD020106 | LOC101348697[nr]\|HCG_1782854[hs] |
| AMEX60DD052285 | LOC112547415[nr]\|ZNF511[hs] |
| AMEX60DD014462 | LOC106548140[nr]\|AP3D1[hs] |
| AMEX60DD006605 | AMEX60DD006605 |
| AMEX60DDU001010298 | AMEX60DDU001010298 |
| AMEX60DD051463 | AMEX60DD051463 |
| AMEX60DD037772 | BTK |
| AMEX60DD047709 | AMEX60DD047709 |
| AMEX60DDU001014414 | CCDC57[nr] |
| AMEX60DDU001004209 | AMEX60DDU001004209 |
| AMEX60DDU001018903 | AMEX60DDU001018903 |
| AMEX60DDU001018138 | AMEX60DDU001018138 |
| AMEX60DDU001022390 | AMEX60DDU001022390 |
| AMEX60DD014180 | TPM4 |
| AMEX60DD047390 | RPL23A |
| AMEX60DDU001032935 | LOC102361187[nr] |
| AMEX60DDU001034034 | AMEX60DDU001034034 |
| AMEX60DD046838 | LOC115470658[nr]\|KLHL13[hs] |
| AMEX60DD045581 | TEC |
| AMEX60DDU001004521 | LOC114443000[nr] |

| | |
|---|---|
| AMEX60DDU001024767 | AMEX60DDU001024767 |
| AMEX60DDU001030989 | AMEX60DDU001030989 |
| AMEX60DDU001020971 | AMEX60DDU001020971 |
| AMEX60DDU001012572 | AMEX60DDU001012572 |
| AMEX60DD028838 | ZCCHC10 |
| AMEX60DD053401 | ABRAXAS2 |
| AMEX60DDU001012810 | UY3_01552[nr] |
| AMEX60DDU001035441 | AMEX60DDU001035441 |
| AMEX60DD037601 | LOC115093992[nr]\|CXORF21[hs] |
| AMEX60DDU001042129 | MEA1 |
| AMEX60DD049017 | RCBTB2 |
| AMEX60DD023228 | CAMK1 |
| AMEX60DDU001031326 | LOC116059065[nr] |
| AMEX60DD024873 | AMEX60DD024873 |
| AMEX60DD016481 | AMEX60DD016481 |
| AMEX60DDU001013137 | AMEX60DDU001013137 |
| AMEX60DD013102 | TAF6 |
| AMEX60DDU001023968 | AMEX60DDU001023968 |
| AMEX60DD023480 | AMEX60DD023480 |
| AMEX60DD007603 | AMEX60DD007603 |
| AMEX60DDU001042115 | AMEX60DDU001042115 |
| AMEX60DDU001018787 | AMEX60DDU001018787 |
| AMEX60DDU001017230 | AMEX60DDU001017230 |
| AMEX60DDU001024241 | AMEX60DDU001024241 |
| AMEX60DD008928 | LOC114767421[nr]\|CD300A[hs] |
| AMEX60DD006571 | AMEX60DD006571 |
| AMEX60DD023967 | CELAPHUS_00017024[nr]\|OMD[hs] |
| AMEX60DDU001018598 | AMEX60DDU001018598 |
| AMEX60DD036951 | LOC115094469[nr]\|ARHGAP20[hs] |
| AMEX60DDU001012653 | SLC41A2 |
| AMEX60DDU001031518 | LOC106702273[nr] |
| AMEX60DD013595 | AMEX60DD013595 |
| AMEX60DDU001036485 | AMEX60DDU001036485 |
| AMEX60DDU001037255 | LOC115088534[nr]\|HARBI1[hs] |
| AMEX60DD053903 | AMEX60DD053903 |
| AMEX60DDU001018119 | AMEX60DDU001018119 |
| AMEX60DD035209 | LTBP1 |
| AMEX60DDU001015775 | AMEX60DDU001015775 |
| AMEX60DD052377 | MFAP2 |
| AMEX60DDU001005361 | LOC106098505[nr] |
| AMEX60DD024967 | RCE1 |
| AMEX60DDU001008921 | AMEX60DDU001008921 |
| AMEX60DD045905 | LOC104636378[nr]\|JAKMIP1[hs] |
| AMEX60DD048232 | AMEX60DD048232 |
| AMEX60DDU001022353 | LOC115356628[nr] |

| | |
|---|---|
| AMEX60DDU001022536 | AMEX60DDU001022536 |
| AMEX60DD034700 | AMEX60DD034700 |
| AMEX60DD045492 | LOC111947684[nr] |
| AMEX60DDU001003466 | POLYMERASE[nr]\|POLM[hs] |
| AMEX60DDU001002331 | AMEX60DDU001002331 |
| AMEX60DDU001002147 | LOC112545447[nr] |
| AMEX60DD009267 | LOC115457992[nr] |
| AMEX60DDU001015891 | AMEX60DDU001015891 |
| AMEX60DD003965 | AMEX60DD003965 |
| AMEX60DD005146 | ROHU_010238[nr] |
| AMEX60DDU001008340 | AMEX60DDU001008340 |
| AMEX60DDU001001763 | AMEX60DDU001001763 |
| AMEX60DD007848 | AMEX60DD007848 |
| AMEX60DD005637 | PIGV |
| AMEX60DDU001023351 | AMEX60DDU001023351 |
| AMEX60DDU001029352 | AMEX60DDU001029352 |
| AMEX60DDU001027289 | RTKN[nr] |
| AMEX60DD054787 | ABR |
| AMEX60DD054121 | AATF |
| AMEX60DD045956 | DR999_PMT06920[nr]\|ACOX3[hs] |
| AMEX60DD007830 | NEDD1 |
| AMEX60DD045661 | RPL9 |
| AMEX60DD021238 | LOC115476152[nr]\|MICALL2[hs] |
| AMEX60DDU001003736 | AMEX60DDU001003736 |
| AMEX60DD020142 | LOC107106186[nr] |
| AMEX60DDU001010775 | AMEX60DDU001010775 |
| AMEX60DDU001008627 | AMEX60DDU001008627 |
| AMEX60DDU001035525 | AMEX60DDU001035525 |
| AMEX60DD049664 | DLG2 |
| AMEX60DDU001016576 | LOC109108976[nr] |
| AMEX60DDU001040616 | LSM3 |
| AMEX60DD042317 | EIF4A1 |
| AMEX60DDU001018090 | AMEX60DDU001018090 |
| AMEX60DD034932 | MPC1.S[nr] |
| AMEX60DD053781 | VMD2[nr] |
| AMEX60DDU001006439 | AMEX60DDU001006439 |
| AMEX60DD029423 | LOC115482481[nr]\|ZNF300[hs] |
| AMEX60DDU001041714 | AMEX60DDU001041714 |
| AMEX60DD045793 | LOC114069878[nr]\|SLIT2[hs] |
| AMEX60DDU001033824 | LOC114865611[nr]\|ERV3-2[hs] |
| AMEX60DD056759 | LOC112967127[nr]\|ZNF420[hs] |
| AMEX60DD054946 | INPP5K |
| AMEX60DD027881 | AMEX60DD027881 |
| AMEX60DDU001016268 | AMEX60DDU001016268 |
| AMEX60DD056392 | LOC109283974[nr] |

| | |
| --- | --- |
| AMEX60DDU001039238 | UY3_00202[nr] |
| AMEX60DD006173 | LOC107589444[nr]\|EEF1A1[hs] |
| AMEX60DDU001031312 | LOC112546540[nr] |
| AMEX60DD021610 | AMEX60DD021610 |
| AMEX60DDU001013833 | AMEX60DDU001013833 |
| AMEX60DD039471 | LOC103774666[nr] |
| AMEX60DD007483 | EOD39_13067[nr] |
| AMEX60DDU001022876 | AMEX60DDU001022876 |
| AMEX60DD043052 | ERCC6L2[nr]\|C9ORF102[hs] |
| AMEX60DDU001034162 | RTL1[hs] |
| AMEX60DDU001014269 | AMEX60DDU001014269 |
| AMEX60DD056437 | LOC102990852[nr] |
| AMEX60DDU001010073 | AMEX60DDU001010073 |
| AMEX60DDU001021406 | AMEX60DDU001021406 |
| AMEX60DDU001007288 | AMEX60DDU001007288 |
| AMEX60DD000751 | USP30 |
| AMEX60DD056021 | LOC114604297[nr]\|INSIG2[hs] |
| AMEX60DDU001002088 | AMEX60DDU001002088 |
| AMEX60DDU001034972 | SPECC1[nr] |
| AMEX60DD034459 | AMEX60DD034459 |
| AMEX60DDU001017227 | RTL1[hs] |
| AMEX60DDU001020063 | AMEX60DDU001020063 |
| AMEX60DDU001031572 | LOC102461666[nr] |
| AMEX60DDU001004959 | AMEX60DDU001004959 |
| AMEX60DD054139 | ATP2A3 |
| AMEX60DD048946 | PCDH8[hs] |
| AMEX60DD010797 | KIFC1 |
| AMEX60DD018162 | TRMT1L |
| AMEX60DD053246 | SHTN1 |
| AMEX60DD007020 | DGKI |
| AMEX60DDU001013790 | AMEX60DDU001013790 |
| AMEX60DDU001041378 | AMEX60DDU001041378 |
| AMEX60DDU001019143 | UFSP2 |
| AMEX60DD048281 | PCID2[hs] |
| AMEX60DD053091 | SMC3 |
| AMEX60DD007099 | OSBP |
| AMEX60DD032684 | RPL15 |
| AMEX60DDU001001711 | AMEX60DDU001001711 |
| AMEX60DD054477 | POLR2J |
| AMEX60DDU001022224 | AMEX60DDU001022224 |
| AMEX60DDU001039814 | AMEX60DDU001039814 |
| AMEX60DD003832 | RPS17 |
| AMEX60DDU001039806 | AMEX60DDU001039806 |
| AMEX60DDU001001237 | AMEX60DDU001001237 |
| AMEX60DD048587 | SHROOM2 |

| | |
| --- | --- |
| AMEX60DD031083 | AMEX60DD031083 |
| AMEX60DDU001028267 | AADAC |
| AMEX60DDU001025221 | AMEX60DDU001025221 |
| AMEX60DDU001019632 | AMEX60DDU001019632 |
| AMEX60DD042245 | TRIM23 |
| AMEX60DDU001004713 | AMEX60DDU001004713 |
| AMEX60DD049295 | GTF3A |
| AMEX60DDU001021292 | AMEX60DDU001021292 |
| AMEX60DD023216 | CPNE9 |
| AMEX60DDU001030257 | LOC106585550[nr] |
| AMEX60DDU001008803 | RPL14 |
| AMEX60DD031387 | SGSH |
| AMEX60DDU001007209 | AMEX60DDU001007209 |
| AMEX60DD001797 | AMEX60DD001797 |
| AMEX60DDU001024137 | AMEX60DDU001024137 |
| AMEX60DD014171 | DPX16_22896[nr] |
| AMEX60DD015490 | DPX16_22896[nr] |
| AMEX60DD015997 | DPX16_22896[nr] |
| AMEX60DD016199 | DPX16_22896[nr] |
| AMEX60DDU001038520 | LOC100091920[nr]\|MFSD14A[hs] |
| AMEX60DDU001012154 | AMEX60DDU001012154 |
| AMEX60DD035023 | REV3L |
| AMEX60DD046520 | LOC100675731[nr]\|ZNF84[hs] |
| AMEX60DD020974 | LOC102352461[nr]\|EMC3[hs] |
| AMEX60DDU001009716 | AMEX60DDU001009716 |
| AMEX60DD012438 | LOC103064977[nr]\|ZNF300[hs] |
| AMEX60DD035679 | MTIF2 |
| AMEX60DDU001038548 | DPX16_4352[nr] |
| AMEX60DDU001038956 | AB205_0134110[nr] |
| AMEX60DD021415 | PRKAG2 |
| AMEX60DD007368 | ZDHHC5 |
| AMEX60DDU001012646 | AMEX60DDU001012646 |
| AMEX60DDU001040070 | AMEX60DDU001040070 |
| AMEX60DDU001041048 | LOC101944505[nr] |
| AMEX60DDU001040961 | AMEX60DDU001040961 |
| AMEX60DDU001000846 | AMEX60DDU001000846 |
| AMEX60DDU001005259 | EED |
| AMEX60DDU001015471 | AMEX60DDU001015471 |
| AMEX60DD055908 | AMEX60DD055908 |
| AMEX60DD042832 | DR999_PMT03867[nr]\|HSD17B4[hs] |
| AMEX60DDU001006610 | AMEX60DDU001006610 |
| AMEX60DDU001025138 | LOC100491442[nr]\|HARBI1[hs] |
| AMEX60DD022739 | POMGNT2 |
| AMEX60DDU001004854 | DR999_PMT02123[nr]\|FAXC[hs] |
| AMEX60DD003990 | CPLX3 |

| | |
| --- | --- |
| AMEX60DDU001037495 | AMEX60DDU001037495 |
| AMEX60DDU001003492 | AMEX60DDU001003492 |
| AMEX60DD001338 | LOC115469267[nr]\|LOC727726[hs] |
| AMEX60DDU001008679 | AMEX60DDU001008679 |
| AMEX60DD048578 | LOC104063751[nr]\|NLGN4X[hs] |
| AMEX60DDU001037550 | AMEX60DDU001037550 |
| AMEX60DDU001037091 | AMEX60DDU001037091 |
| AMEX60DDU001012846 | AMEX60DDU001012846 |
| AMEX60DDU001018908 | AMEX60DDU001018908 |
| AMEX60DDU001029726 | N/A |
| AMEX60DD043180 | ALDH1A1[nr] |
| AMEX60DD005284 | ZNF408 |
| AMEX60DDU001027550 | LOC105357518[nr] |
| AMEX60DD015572 | EDC4 |
| AMEX60DDU001031228 | AMEX60DDU001031228 |
| AMEX60DD005191 | CD82.S[nr]\|CD82[hs] |
| AMEX60DD052850 | EXOSC1 |
| AMEX60DD008181 | SLC35E3 |
| AMEX60DD007260 | LOC115074884[nr]\|TMEM176B[hs] |
| AMEX60DD039332 | AMEX60DD039332 |
| AMEX60DD033945 | DR999_PMT14959[nr]\|CASP8AP2[hs] |
| AMEX60DDU001036310 | AMEX60DDU001036310 |
| AMEX60DD040243 | ATP6V1C1 |
| AMEX60DDU001000396 | AMEX60DDU001000396 |
| AMEX60DDU001024865 | AMEX60DDU001024865 |
| AMEX60DD018111 | AMEX60DD018111 |
| AMEX60DD039407 | CEP192 |
| AMEX60DDU001003626 | AMEX60DDU001003626 |
| AMEX60DDU001028019 | AMEX60DDU001028019 |
| AMEX60DDU001020511 | AMEX60DDU001020511 |
| AMEX60DD030764 | SEC14L1 |
| AMEX60DDU001024193 | AMEX60DDU001024193 |
| AMEX60DD040770 | LOC102931330[nr] |
| AMEX60DDU001006697 | AMEX60DDU001006697 |
| AMEX60DD051623 | LOC114595149[nr] |
| AMEX60DD042323 | LOC115461883[nr]\|WDR41[hs] |
| AMEX60DD039734 | LYN |
| AMEX60DD005505 | AMEX60DD005505 |
| AMEX60DD050327 | CRAT |
| AMEX60DD002034 | XRN1 |
| AMEX60DDU001034092 | AMEX60DDU001034092 |
| AMEX60DD035383 | DR999_PMT16370[nr]\|PEX13[hs] |
| AMEX60DDU001012623 | AMEX60DDU001012623 |
| AMEX60DDU001016937 | AMEX60DDU001016937 |
| AMEX60DDU001035213 | AMEX60DDU001035213 |

| | |
| --- | --- |
| AMEX60DD054005 | LOC101358319[nr]\|SPA17[hs] |
| AMEX60DD048808 | SCEL |
| AMEX60DD038346 | PRPF4B[nr] |
| AMEX60DD008244 | CUNH12ORF66[nr]\|C12ORF66[hs] |
| AMEX60DD032303 | LOC115489950[nr]\|ZNF84[hs] |
| AMEX60DDU001034077 | AMEX60DDU001034077 |
| AMEX60DD055645 | UBR3 |
| AMEX60DDU001009388 | LOC108697129[nr] |
| AMEX60DD055668 | METAP1D |
| AMEX60DDU001001715 | AMEX60DDU001001715 |
| AMEX60DDU001021375 | AMEX60DDU001021375 |
| AMEX60DD006552 | CRY1 |
| AMEX60DDU001040222 | LOC115081112[nr] |
| AMEX60DDU001039522 | AMEX60DDU001039522 |
| AMEX60DDU001003301 | AMEX60DDU001003301 |
| AMEX60DD048276 | LOC104056669[nr]\|GRTP1[hs] |
| AMEX60DD027944 | AMEX60DD027944 |
| AMEX60DD036146 | MARK1 |
| AMEX60DDU001034317 | AMEX60DDU001034317 |
| AMEX60DDU001001622 | LOC115079566[nr]\|ACSBG1[hs] |
| AMEX60DDU001025733 | LOC102461666[nr] |
| AMEX60DDU001036417 | ATP5MG |
| AMEX60DD023508 | RPL32 |
| AMEX60DDU001030611 | AMEX60DDU001030611 |
| AMEX60DD017990 | N/A |
| AMEX60DD011884 | AMEX60DD011884 |
| AMEX60DD013282 | DNAJA1 |
| AMEX60DDU001005720 | AMEX60DDU001005720 |
| AMEX60DDU001031244 | AMEX60DDU001031244 |
| AMEX60DD036346 | AB205_0002040[nr]\|DAAM1[hs] |
| AMEX60DD046649 | LOC90346 |
| AMEX60DDU001028099 | AMEX60DDU001028099 |
| AMEX60DD004712 | RPS13 |
| AMEX60DD055294 | TBCCD1 |
| AMEX60DD037731 | AMEX60DD037731 |
| AMEX60DD021090 | SLC38A5[nr]\|SLC38A3[hs] |
| AMEX60DDU001031692 | AMEX60DDU001031692 |
| AMEX60DD005970 | DLGAP3 |
| AMEX60DD048887 | PABPC1 |
| AMEX60DDU001032575 | LOC102461666[nr] |
| AMEX60DD011833 | TRIM9 |
| AMEX60DDU001006441 | AMEX60DDU001006441 |
| AMEX60DD008040 | AMEX60DD008040 |
| AMEX60DDU001009996 | AMEX60DDU001009996 |
| AMEX60DD022232 | AMEX60DD022232 |

| | |
|---|---|
| AMEX60DDU001025714 | AMEX60DDU001025714 |
| AMEX60DD000532 | BICDL1 |
| AMEX60DDU001008754 | AMEX60DDU001008754 |
| AMEX60DDU001034282 | AMEX60DDU001034282 |
| AMEX60DDU001014394 | AMEX60DDU001014394 |
| AMEX60DDU001008323 | AMEX60DDU001008323 |
| AMEX60DDU001002403 | LOC105731161[nr] |
| AMEX60DDU001012723 | AMEX60DDU001012723 |
| AMEX60DD045486 | SGCZ |
| AMEX60DD028462 | TUFM[nr] |
| AMEX60DD050600 | AMEX60DD050600 |
| AMEX60DDU001039662 | AMEX60DDU001039662 |
| AMEX60DD016578 | CBLN1[nr] |
| AMEX60DD048467 | PRDX4[nr] |
| AMEX60DD031156 | CEP112 |
| AMEX60DD011412 | ATG2B |
| AMEX60DDU001033759 | AMEX60DDU001033759 |
| AMEX60DDU001037443 | AMEX60DDU001037443 |
| AMEX60DD037506 | AMEX60DD037506 |
| AMEX60DDU001002819 | AMEX60DDU001002819 |
| AMEX60DDU001032045 | AMEX60DDU001032045 |
| AMEX60DDU001039813 | AMEX60DDU001039813 |
| AMEX60DD002577 | PLPP5 |
| AMEX60DDU001023832 | LOC109200410[nr] |
| AMEX60DD002562 | EIF4EBP1 |
| AMEX60DDU001039148 | AMEX60DDU001039148 |
| AMEX60DD015515 | N/A |
| AMEX60DD002595 | AMEX60DD002595 |
| AMEX60DD053666 | LOC115073865[nr]\|NNMT[hs] |
| AMEX60DDU001035445 | AMEX60DDU001035445 |
| AMEX60DDU001007394 | AMEX60DDU001007394 |
| AMEX60DD052078 | EPHA8 |
| AMEX60DD009977 | LOC107077156[nr]\|CFAP97D1[hs] |
| AMEX60DD018188 | LOC115471913[nr]\|FMO5[hs] |
| AMEX60DDU001022808 | LOC115080906[nr] |
| AMEX60DDU001033102 | LOC108784099[nr]\|HARBI1[hs] |
| AMEX60DD045317 | WDR17[hs] |
| AMEX60DDU001022005 | AMEX60DDU001022005 |
| AMEX60DD002003 | AMEX60DD002003 |
| AMEX60DDU001029749 | N/A |
| AMEX60DD055471 | IQCA1 |
| AMEX60DD036269 | LOC107572204[nr]\|H3-3A[hs] |
| AMEX60DD015110 | AMEX60DD015110 |
| AMEX60DD018455 | PDE4DIP |
| AMEX60DDU001040481 | LOC109109345[nr] |

| | |
|---|---|
| AMEX60DDU001027187 | AMEX60DDU001027187 |
| AMEX60DDU001010757 | LOC108802514[nr]\|ZNF268[hs] |
| AMEX60DD011219 | PRIMA1 |
| AMEX60DDU001000144 | AMEX60DDU001000144 |
| AMEX60DD035785 | AMEX60DD035785 |
| AMEX60DD000166 | TRMT2A |
| AMEX60DDU001016404 | AMEX60DDU001016404 |
| AMEX60DDU001001795 | AMEX60DDU001001795 |
| AMEX60DDU001026497 | LOC116219103[nr] |
| AMEX60DD000680 | PHETA2[nr]\|PHETA1[hs] |
| AMEX60DDU001001231 | AMEX60DDU001001231 |
| AMEX60DDU001006739 | AMEX60DDU001006739 |
| AMEX60DD025208 | LGALS12[nr] |
| AMEX60DD055040 | NRP2 |
| AMEX60DD019968 | AMEX60DD019968 |
| AMEX60DD006055 | KHDRBS1 |
| AMEX60DD050858 | LOC102932760[nr]\|FCN1[hs] |
| AMEX60DDU001032754 | AMEX60DDU001032754 |
| AMEX60DD055203 | GLS[hs] |
| AMEX60DD050063 | LOC115468238[nr]\|FBXW7[hs] |
| AMEX60DDU001003762 | AMEX60DDU001003762 |
| AMEX60DD025690 | SLC29A4 |
| AMEX60DD051784 | LOC109522705[nr]\|LOC105373926[hs] |
| AMEX60DD040466 | AMEX60DD040466 |
| AMEX60DD012556 | AMEX60DD012556 |
| AMEX60DD023086 | AMEX60DD023086 |
| AMEX60DDU001034743 | LOC115384260[nr] |
| AMEX60DD028849 | SHROOM1[nr]\|SHROOM3[hs] |
| AMEX60DDU001019955 | AMEX60DDU001019955 |
| AMEX60DD008047 | CEP41 |
| AMEX60DD020352 | PIGQ |
| AMEX60DDU001027073 | AMEX60DDU001027073 |
| AMEX60DDU001010063 | AMEX60DDU001010063 |
| AMEX60DDU001019355 | AMEX60DDU001019355 |
| AMEX60DD044551 | MAML3 |
| AMEX60DDU001038751 | AMEX60DDU001038751 |
| AMEX60DD047274 | AMEX60DD047274 |
| AMEX60DD038025 | BBS9 |
| AMEX60DD022526 | RPS4X |
| AMEX60DD048253 | AMEX60DD048253 |
| AMEX60DD043442 | RIC1 |
| AMEX60DD012762 | AMEX60DD012762 |
| AMEX60DD009768 | AMEX60DD009768 |
| AMEX60DD023805 | A306_00009022[nr]\|CADPS[hs] |
| AMEX60DDU001018337 | AMEX60DDU001018337 |

| | |
|---|---|
| AMEX60DD048622 | UGGT2 |
| AMEX60DDU001035787 | AMEX60DDU001035787 |
| AMEX60DDU001000154 | AMEX60DDU001000154 |
| AMEX60DDU001003605 | AMEX60DDU001003605 |
| AMEX60DD033341 | DV515_00000735[nr]\|RPS7[hs] |
| AMEX60DDU001007087 | IP6K3[nr] |
| AMEX60DDU001025403 | AMEX60DDU001025403 |
| AMEX60DD000145 | GP1BB[nr] |
| AMEX60DD040869 | AMEX60DD040869 |
| AMEX60DD026595 | EOD39_14575[nr] |
| AMEX60DD053269 | BAG3[nr] |
| AMEX60DDU001017149 | AMEX60DDU001017149 |
| AMEX60DD056502 | LOC114789635[nr]\|ZNF658[hs] |
| AMEX60DDU001024604 | LOC102461666[nr] |
| AMEX60DD016218 | SHANK1[nr] |
| AMEX60DDU001033531 | AMEX60DDU001033531 |
| AMEX60DDU001030089 | AMEX60DDU001030089 |
| AMEX60DD046360 | LOC114588514[nr]\|TRIM39[hs] |
| AMEX60DD039451 | AMEX60DD039451 |
| AMEX60DDU001034039 | AMEX60DDU001034039 |
| AMEX60DD005649 | AMEX60DD005649 |
| AMEX60DD048116 | AMEX60DD048116 |
| AMEX60DD018796 | LOC115099712[nr]\|FRRS1[hs] |
| AMEX60DD005483 | PTPRU |
| AMEX60DDU001031550 | AMEX60DDU001031550 |
| AMEX60DD029059 | HBEGF |
| AMEX60DD014267 | LOC114443000[nr] |
| AMEX60DD004426 | ROHU_017820[nr]\|POLR2L[hs] |
| AMEX60DDU001026619 | AMEX60DDU001026619 |
| AMEX60DDU001042021 | LOC106705246[nr] |
| AMEX60DD026026 | DV515_00015001[nr]\|SETD2[hs] |
| AMEX60DDU001024212 | AMEX60DDU001024212 |
| AMEX60DDU001023870 | AMEX60DDU001023870 |
| AMEX60DDU001000942 | AMEX60DDU001000942 |
| AMEX60DD023241 | AMEX60DD023241 |
| AMEX60DD038698 | AMEX60DD038698 |
| AMEX60DDU001041457 | AMEX60DDU001041457 |
| AMEX60DDU001018159 | AMEX60DDU001018159 |
| AMEX60DDU001002330 | AMEX60DDU001002330 |
| AMEX60DDU001007793 | AMEX60DDU001007793 |
| AMEX60DD029810 | AMEX60DD029810 |
| AMEX60DDU001006460 | SMYD3 |
| AMEX60DD008912 | CAPZA1 |
| AMEX60DDU001028342 | AMEX60DDU001028342 |
| AMEX60DD036891 | DLG3 |

| | |
|---|---|
| AMEX60DDU001020510 | AMEX60DDU001020510 |
| AMEX60DD049724 | CAPN5 |
| AMEX60DD054404 | MMP28 |
| AMEX60DDU001017848 | AMEX60DDU001017848 |
| AMEX60DDU001002928 | AMEX60DDU001002928 |
| AMEX60DDU001010292 | SELENOF |
| AMEX60DD044539 | DR999_PMT00215[nr]\|CLGN[hs] |
| AMEX60DDU001038318 | AMEX60DDU001038318 |
| AMEX60DDU001041031 | AMEX60DDU001041031 |
| AMEX60DD010934 | AMEX60DD010934 |
| AMEX60DD004050 | ETFA |
| AMEX60DD006984 | LOC115478063[nr] |
| AMEX60DD041941 | OSMR |
| AMEX60DDU001020950 | LOC108698892[nr]\|ERV3-2[hs] |
| AMEX60DD050438 | AK8 |
| AMEX60DDU001002054 | ROHU_016906[nr] |
| AMEX60DD022859 | TMLHE |
| AMEX60DD011258 | D5F01_LYC25363[nr] |
| AMEX60DD050635 | KCNT1.S[nr]\|KCNT1[hs] |
| AMEX60DD023872 | DNASE1L3 |
| AMEX60DD029913 | LOC108510549[nr]\|SMARCC2[hs] |
| AMEX60DDU001023488 | LOC114865611[nr]\|LOC105373926[hs] |
| AMEX60DDU001033943 | AMEX60DDU001033943 |
| AMEX60DDU001029900 | LOC115088534[nr]\|HARBI1[hs] |
| AMEX60DD042670 | AMEX60DD042670 |
| AMEX60DD046624 | AB205_0199370[nr]\|ZNF717[hs] |
| AMEX60DD010310 | LOC115459237[nr]\|PNMT[hs] |
| AMEX60DD019940 | TMEM69[nr] |
| AMEX60DDU001015957 | AMEX60DDU001015957 |
| AMEX60DD014087 | RAB3A |
| AMEX60DD025053 | KAT5 |
| AMEX60DD024239 | NICN1 |
| AMEX60DD001881 | AMEX60DD001881 |
| AMEX60DDU001020766 | LOC111606787[nr]\|ENV[hs] |
| AMEX60DDU001020564 | LOC340211[hs] |
| AMEX60DDU001006353 | AMEX60DDU001006353 |
| AMEX60DD005573 | RCC1.L[nr]\|RCC1[hs] |
| AMEX60DD033098 | LOC105357518[nr] |
| AMEX60DD040665 | AMEX60DD040665 |
| AMEX60DDU001039833 | LOC103586443[nr]\|SNTB2[hs] |
| AMEX60DDU001015265 | AMEX60DDU001015265 |
| AMEX60DDU001034570 | AMEX60DDU001034570 |
| AMEX60DDU001025428 | AMEX60DDU001025428 |
| AMEX60DDU001004386 | LOC102461666[nr] |
| AMEX60DD004065 | ACSBG1 |

| | |
| --- | --- |
| AMEX60DDU001014347 | AMEX60DDU001014347 |
| AMEX60DD035327 | COG2 |
| AMEX60DDU001002077 | AMEX60DDU001002077 |
| AMEX60DD015945 | LOC115108788[nr] |
| AMEX60DD024905 | LOC115083636[nr]\|ZNF208[hs] |
| AMEX60DD024862 | AMEX60DD024862 |
| AMEX60DD045402 | ANKRD37 |
| AMEX60DDU001019416 | D9C73_028124[nr] |
| AMEX60DD021805 | ZEB1 |
| AMEX60DD044446 | SLC44A1 |
| AMEX60DD006692 | AEBP2 |
| AMEX60DD047756 | GABRA5 |
| AMEX60DDU001004814 | LOC112547415[nr] |
| AMEX60DD047152 | AMEX60DD047152 |
| AMEX60DDU001037377 | AMEX60DDU001037377 |
| AMEX60DDU001041511 | AMEX60DDU001041511 |
| AMEX60DD041607 | LOC115461833[nr] |
| AMEX60DD021206 | AMEX60DD021206 |
| AMEX60DDU001028428 | AMEX60DDU001028428 |
| AMEX60DDU001036692 | LOC109141055[nr]\|ERVV-1[hs] |
| AMEX60DDU001028371 | AMEX60DDU001028371 |
| AMEX60DDU001017593 | AMEX60DDU001017593 |
| AMEX60DD052419 | DR999_PMT14336[nr] |
| AMEX60DDU001026832 | AMEX60DDU001026832 |
| AMEX60DDU001020890 | AMEX60DDU001020890 |
| AMEX60DD047760 | OCA2 |
| AMEX60DD028490 | RABEP2 |
| AMEX60DD018761 | AMEX60DD018761 |
| AMEX60DDU001008930 | ASIC4 |
| AMEX60DD050119 | LOC114789697[nr]\|ZNF551[hs] |
| AMEX60DD037470 | AMEX60DD037470 |
| AMEX60DD006848 | IPO8 |
| AMEX60DDU001006101 | AMEX60DDU001006101 |
| AMEX60DD008597 | AMEX60DD008597 |
| AMEX60DDU001042057 | AMEX60DDU001042057 |
| AMEX60DDU001023766 | LYSMD4.L[nr]\|LYSMD4[hs] |
| AMEX60DDU001011034 | LIG3 |
| AMEX60DDU001009484 | AMEX60DDU001009484 |
| AMEX60DDU001038756 | AMEX60DDU001038756 |
| AMEX60DDU001015485 | LOC114595149[nr] |
| AMEX60DD037564 | FNDC3B[hs] |
| AMEX60DD010140 | AMEX60DD010140 |
| AMEX60DDU001018385 | AMEX60DDU001018385 |
| AMEX60DDU001000748 | AMEX60DDU001000748 |
| AMEX60DD000251 | HCG_1999854[hs] |

| | |
| --- | --- |
| AMEX60DD004116 | NRG4 |
| AMEX60DD023331 | ARIH2 |
| AMEX60DD054937 | RILP |
| AMEX60DDU001010059 | AMEX60DDU001010059 |
| AMEX60DD008878 | TAFA3[nr]\|TAFA2[hs] |
| AMEX60DD046008 | AMEX60DD046008 |
| AMEX60DD028261 | ZNF668 |
| AMEX60DDU001027953 | AMEX60DDU001027953 |
| AMEX60DDU001035182 | LOC115472739[nr] |
| AMEX60DD006342 | PDZRN4 |
| AMEX60DDU001000826 | AMEX60DDU001000826 |
| AMEX60DD016297 | LOC108792102[nr]\|MOB2[hs] |
| AMEX60DDU001014433 | AMEX60DDU001014433 |
| AMEX60DDU001037788 | AMEX60DDU001037788 |
| AMEX60DDU001042259 | LOC102461666[nr] |
| AMEX60DDU001030666 | AMEX60DDU001030666 |
| AMEX60DDU001029128 | ROHU_026682[nr] |
| AMEX60DDU001041169 | SMC1B[nr] |
| AMEX60DD022816 | COLQ |
| AMEX60DDU001004790 | AMEX60DDU001004790 |
| AMEX60DDU001022911 | DPX16_2238[nr] |
| AMEX60DDU001037216 | AMEX60DDU001037216 |
| AMEX60DD038969 | AMEX60DD038969 |
| AMEX60DD018438 | SCYL3 |
| AMEX60DDU001033657 | LOC115464601[nr] |
| AMEX60DDU001031020 | AMEX60DDU001031020 |
| AMEX60DDU001003212 | AMEX60DDU001003212 |
| AMEX60DDU001021431 | AMEX60DDU001021431 |
| AMEX60DDU001000759 | AMEX60DDU001000759 |
| AMEX60DD050924 | LOC100022070[nr] |
| AMEX60DDU001032145 | LOC115084588[nr] |
| AMEX60DD043427 | MTAP[nr] |
| AMEX60DD001689 | SENP5 |
| AMEX60DDU001038107 | AMEX60DDU001038107 |
| AMEX60DD011197 | PARPI_0009121[nr]\|SAMD15[hs] |
| AMEX60DD043937 | LOC115092255[nr]\|ZBTB49[hs] |
| AMEX60DD027499 | TNNC2.L[nr]\|TNNC2[hs] |
| AMEX60DD027048 | SOX18 |
| AMEX60DD001030 | SLC8B1 |
| AMEX60DDU001032929 | AMEX60DDU001032929 |
| AMEX60DD002824 | AMEX60DD002824 |
| AMEX60DD026859 | N/A |
| AMEX60DDU001041750 | LOC115470869[nr] |
| AMEX60DDU001027578 | AMEX60DDU001027578 |
| AMEX60DD033224 | ROCK2 |

| | |
|---|---|
| AMEX60DD006646 | LOC115089199[nr]\|CALD1[hs] |
| AMEX60DD050910 | AMEX60DD050910 |
| AMEX60DDU001010555 | AMEX60DDU001010555 |
| AMEX60DDU001025605 | AMEX60DDU001025605 |
| AMEX60DDU001025429 | AMEX60DDU001025429 |
| AMEX60DD053439 | LOC103281476[nr]\|ZNF850[hs] |
| AMEX60DD044261 | BANK1 |
| AMEX60DDU001025894 | AMEX60DDU001025894 |
| AMEX60DDU001014446 | ROHU_014185[nr] |
| AMEX60DD001882 | AMEX60DD001882 |
| AMEX60DD052193 | SAMD8 |
| AMEX60DDU001035953 | AMEX60DDU001035953 |
| AMEX60DD031960 | AMEX60DD031960 |
| AMEX60DDU001029126 | GSONMT00045911001[nr]\|NAG13[hs] |
| AMEX60DD028604 | AMEX60DD028604 |
| AMEX60DDU001029463 | LOC115134013[nr] |
| AMEX60DD045670 | WDR19 |
| AMEX60DDU001006000 | AMEX60DDU001006000 |
| AMEX60DD018086 | LIPE |
| AMEX60DD023112 | LOC115094265[nr]\|ZNF10[hs] |
| AMEX60DD038417 | AMEX60DD038417 |
| AMEX60DDU001034919 | LOC115084588[nr] |
| AMEX60DDU001030526 | AMEX60DDU001030526 |
| AMEX60DDU001018507 | AMEX60DDU001018507 |
| AMEX60DDU001001249 | AMEX60DDU001001249 |
| AMEX60DD027179 | AMEX60DD027179 |
| AMEX60DDU001012062 | AMEX60DDU001012062 |
| AMEX60DDU001027620 | AMEX60DDU001027620 |
| AMEX60DD048813 | MYCBP2 |
| AMEX60DDU001025508 | AMEX60DDU001025508 |
| AMEX60DD035033 | LOC101933606[nr]\|CTNNA1[hs] |
| AMEX60DD046366 | LOC112120687[nr]\|TRIM41[hs] |
| AMEX60DD027120 | AMEX60DD027120 |
| AMEX60DDU001010517 | ZBED9[hs] |
| AMEX60DD034236 | TAB2 |
| AMEX60DD043153 | MAMDC2 |
| AMEX60DDU001025770 | AMEX60DDU001025770 |
| AMEX60DD041707 | AMEX60DD041707 |
| AMEX60DD047028 | LOC115635205[nr]\|B4GALT3[hs] |
| AMEX60DD019777 | AMEX60DD019777 |
| AMEX60DD019612 | ORC1[nr] |
| AMEX60DD003969 | PPCDC |
| AMEX60DDU001039178 | AMEX60DDU001039178 |
| AMEX60DDU001020421 | AMEX60DDU001020421 |
| AMEX60DDU001026769 | ZFP982[nr]\|ZNF25[hs] |

| | |
|---|---|
| AMEX60DD010996 | AMEX60DD010996 |
| AMEX60DD018617 | RGS8 |
| AMEX60DDU001002388 | AMEX60DDU001002388 |
| AMEX60DD010343 | NR1D1 |
| AMEX60DD044461 | AMEX60DD044461 |
| AMEX60DD019103 | AMEX60DD019103 |
| AMEX60DDU001016778 | LOC115090287[nr] |
| AMEX60DDU001008310 | AMEX60DDU001008310 |
| AMEX60DDU001022598 | AMEX60DDU001022598 |
| AMEX60DDU001008191 | AMEX60DDU001008191 |
| AMEX60DDU001036931 | AMEX60DDU001036931 |
| AMEX60DDU001042232 | AMEX60DDU001042232 |
| AMEX60DD005945 | NCDN |
| AMEX60DD055505 | USP40 |
| AMEX60DD010214 | MRPL10 |
| AMEX60DDU001020335 | AMEX60DDU001020335 |
| AMEX60DD007970 | DNTS_030083[nr] |
| AMEX60DD049380 | AMEX60DD049380 |
| AMEX60DD047164 | LOC115471242[nr]\|B3GALT5[hs] |
| AMEX60DD043683 | SCARB2 |
| AMEX60DD051400 | AMEX60DD051400 |
| AMEX60DDU001023065 | AMEX60DDU001023065 |
| AMEX60DDU001019841 | AMEX60DDU001019841 |
| AMEX60DD026342 | LOC102473117[nr] |
| AMEX60DD043654 | MFHAS1[hs] |
| AMEX60DD014859 | SLC50A1 |
| AMEX60DDU001024405 | AMEX60DDU001024405 |
| AMEX60DDU001004718 | AMEX60DDU001004718 |
| AMEX60DDU001007973 | LOC107111958[nr] |
| AMEX60DD011729 | MGAT2 |
| AMEX60DD054169 | LAT2[nr] |
| AMEX60DD049259 | ALOX5AP |
| AMEX60DDU001042078 | UY3_10192[nr] |
| AMEX60DDU001018346 | AMEX60DDU001018346 |
| AMEX60DD049328 | AMEX60DD049328 |
| AMEX60DD013508 | NDUFS7 |
| AMEX60DD010681 | LOC115085847[nr]\|TRIM39[hs] |
| AMEX60DDU001004658 | LOC115388170[nr] |
| AMEX60DD000629 | AMEX60DD000629 |
| AMEX60DD034255 | AMEX60DD034255 |
| AMEX60DD054071 | AMEX60DD054071 |
| AMEX60DD053204 | AMEX60DD053204 |
| AMEX60DD017089 | LOC109975224[nr] |
| AMEX60DD028794 | AMEX60DD028794 |
| AMEX60DD031713 | AMEX60DD031713 |

| | |
| --- | --- |
| AMEX60DDU001017466 | AMEX60DDU001017466 |
| AMEX60DDU001017622 | UY3_00081[nr] |
| AMEX60DD002878 | KAT6A[nr]\|KAT6B[hs] |
| AMEX60DD006086 | LOC109058100[nr] |
| AMEX60DD036608 | PRDM9[nr]\|ZNF84[hs] |
| AMEX60DDU001038848 | AMEX60DDU001038848 |
| AMEX60DDU001024388 | LOC114595149[nr] |
| AMEX60DD046271 | AMEX60DD046271 |
| AMEX60DD049703 | AMEX60DD049703 |
| AMEX60DDU001006556 | DPX16_21124[nr] |
| AMEX60DD004214 | AKAP13[nr] |
| AMEX60DDU001018560 | AMEX60DDU001018560 |
| AMEX60DDU001033070 | AMEX60DDU001033070 |
| AMEX60DDU001007955 | DPX16_12726[nr] |
| AMEX60DDU001001949 | AMEX60DDU001001949 |
| AMEX60DD005858 | AMEX60DD005858 |
| AMEX60DD016967 | PHLPP2[nr]\|AP1G1[hs] |
| AMEX60DDU001014999 | AMEX60DDU001014999 |
| AMEX60DDU001020973 | AMEX60DDU001020973 |
| AMEX60DD002041 | ATR |
| AMEX60DD053518 | JAM3 |
| AMEX60DD054389 | PEX12 |
| AMEX60DDU001035860 | LOC113406115[nr] |
| AMEX60DDU001003079 | AMEX60DDU001003079 |
| AMEX60DDU001028858 | AMEX60DDU001028858 |
| AMEX60DDU001037681 | LOC112543511[nr] |
| AMEX60DD038613 | RNF152 |
| AMEX60DDU001003508 | LOC106731944[nr] |
| AMEX60DD016895 | AMEX60DD016895 |
| AMEX60DD035512 | AMEX60DD035512 |
| AMEX60DD039016 | NR4A3 |
| AMEX60DD043050 | AMEX60DD043050 |
| AMEX60DDU001022541 | AMEX60DDU001022541 |
| AMEX60DD019659 | ELAVL4 |
| AMEX60DDU001004818 | LOC115090287[nr] |
| AMEX60DD012638 | GSONMT00048522001[nr] |
| AMEX60DDU001001886 | VPS45 |
| AMEX60DD047007 | AMEX60DD047007 |
| AMEX60DD001018 | AMEX60DD001018 |
| AMEX60DDU001006140 | LOC115470590[nr] |
| AMEX60DD020613 | AMEX60DD020613 |
| AMEX60DDU001013961 | AMEX60DDU001013961 |
| AMEX60DDU001015183 | AMEX60DDU001015183 |
| AMEX60DD028583 | AMEX60DD028583 |
| AMEX60DDU001009493 | AMEX60DDU001009493 |

| | |
|---|---|
| AMEX60DD033855 | FBXL4 |
| AMEX60DDU001009262 | AMEX60DDU001009262 |
| AMEX60DD039671 | SNAI2 |
| AMEX60DDU001000300 | AMEX60DDU001000300 |
| AMEX60DD036363 | AMEX60DD036363 |
| AMEX60DDU001026145 | AMEX60DDU001026145 |
| AMEX60DD033718 | DOP1A |
| AMEX60DDU001029342 | AMEX60DDU001029342 |
| AMEX60DD023041 | LOC103281413[nr]\|ZNF84[hs] |
| AMEX60DD009805 | LOC102367162[nr]\|AARSD1[hs] |
| AMEX60DDU001010320 | LOC102450776[nr]\|SLFN13[hs] |
| AMEX60DD044482 | AMEX60DD044482 |
| AMEX60DD013196 | AMEX60DD013196 |
| AMEX60DD006940 | MICAL3 |
| AMEX60DDU001007728 | LOC115791283[nr] |
| AMEX60DD005598 | AHDC1 |
| AMEX60DDU001022367 | LOC111565595[nr] |
| AMEX60DDU001004834 | AMEX60DDU001004834 |
| AMEX60DD015740 | PCP4L1[nr] |
| AMEX60DDU001014496 | AMEX60DDU001014496 |
| AMEX60DD002572 | DDHD2 |
| AMEX60DD007065 | SYN3 |
| AMEX60DDU001040696 | LOC112546943[nr] |
| AMEX60DD040908 | LOC115463231[nr]\|ZNF268[hs] |
| AMEX60DD010288 | M959_11216[nr] |
| AMEX60DDU001034260 | AMEX60DDU001034260 |
| AMEX60DDU001010776 | AMEX60DDU001010776 |
| AMEX60DDU001000417 | LOC110438973[nr] |
| AMEX60DD015206 | NUDT17 |
| AMEX60DD016461 | AMEX60DD016461 |
| AMEX60DD055422 | AMEX60DD055422 |
| AMEX60DD021837 | WAC |
| AMEX60DDU001005664 | AMEX60DDU001005664 |
| AMEX60DD014857 | AMEX60DD014857 |
| AMEX60DDU001009908 | LOC102461666[nr] |
| AMEX60DD033134 | AMEX60DD033134 |
| AMEX60DD031674 | MCOLN1 |
| AMEX60DD003747 | AMEX60DD003747 |
| AMEX60DD051593 | AMEX60DD051593 |
| AMEX60DD026253 | LOC104571220[nr]\|STXBP4[hs] |
| AMEX60DD036543 | MRPL2 |
| AMEX60DD039224 | RPL35A |
| AMEX60DDU001017615 | AMEX60DDU001017615 |
| AMEX60DD035768 | MKKS |
| AMEX60DDU001021210 | LOC103050633[nr]\|A2M[hs] |

| | |
| --- | --- |
| AMEX60DD000226 | ZBED9[hs] |
| AMEX60DD040213 | PABPC1 |
| AMEX60DD030457 | MCM5 |
| AMEX60DD021734 | AMEX60DD021734 |
| AMEX60DDU001023979 | AMEX60DDU001023979 |
| AMEX60DD046940 | HGD |
| AMEX60DDU001015630 | AMEX60DDU001015630 |
| AMEX60DD044376 | AMEX60DD044376 |
| AMEX60DDU001009349 | AMEX60DDU001009349 |
| AMEX60DD041243 | ZNF268[nr]\|ZNF180[hs] |
| AMEX60DD020299 | LOC102373107[nr]\|CORO7[hs] |
| AMEX60DD014940 | CGN |
| AMEX60DDU001002867 | AMEX60DDU001002867 |
| AMEX60DDU001013826 | AMEX60DDU001013826 |
| AMEX60DD030018 | PWWP2A |
| AMEX60DDU001007785 | LOC111559199[nr] |
| AMEX60DD056354 | DNAJB2 |
| AMEX60DDU001036602 | AMEX60DDU001036602 |
| AMEX60DDU001013831 | AMEX60DDU001013831 |
| AMEX60DDU001039098 | LOC112547415[nr] |
| AMEX60DD051038 | NDOR1 |
| AMEX60DDU001037750 | AMEX60DDU001037750 |
| AMEX60DD031304 | PDE6G |
| AMEX60DD012516 | LOC108802014[nr]\|ZNF300[hs] |
| AMEX60DD002153 | DR999_PMT11067[nr]\|NYAP2[hs] |
| AMEX60DDU001026522 | LOC115458170[nr] |
| AMEX60DD020120 | LOC114789697[nr] |
| AMEX60DDU001005737 | AMEX60DDU001005737 |
| AMEX60DD023369 | H1-10[nr] |
| AMEX60DDU001010200 | AMEX60DDU001010200 |
| AMEX60DDU001004991 | AMEX60DDU001004991 |
| AMEX60DDU001010250 | AMEX60DDU001010250 |
| AMEX60DD014135 | AB205_0026330[nr]\|ISYNA1[hs] |
| AMEX60DD016401 | LOC106702273[nr] |
| AMEX60DD006443 | SAMM50 |
| AMEX60DD023408 | AMEX60DD023408 |
| AMEX60DD044593 | AMEX60DD044593 |
| AMEX60DD050853 | GLUL.L[nr]\|GLUL[hs] |
| AMEX60DDU001037833 | AMEX60DDU001037833 |
| AMEX60DD007278 | ACY3 |
| AMEX60DD040152 | LOC102958491[nr]\|UQCRB[hs] |
| AMEX60DD010194 | LOC116219103[nr] |
| AMEX60DDU001006470 | AMEX60DDU001006470 |
| AMEX60DD014362 | AMEX60DD014362 |
| AMEX60DD045791 | AMEX60DD045791 |

| | |
|---|---|
| AMEX60DD056790 | AMEX60DD056790 |
| AMEX60DD023933 | AMEX60DD023933 |
| AMEX60DD028479 | AMEX60DD028479 |
| AMEX60DD046723 | N/A |
| AMEX60DDU001009765 | AMEX60DDU001009765 |
| AMEX60DDU001022330 | AMEX60DDU001022330 |
| AMEX60DD043626 | LOC101931677[nr]\|ZNF180[hs] |
| AMEX60DD040174 | POP1 |
| AMEX60DDU001014714 | LOC107983321[nr] |
| AMEX60DD003336 | XRCC4 |
| AMEX60DD030486 | MRTFA |
| AMEX60DDU001023844 | LOC112546540[nr] |
| AMEX60DDU001021314 | AMEX60DDU001021314 |
| AMEX60DD041008 | AMEX60DD041008 |
| AMEX60DD056659 | AMEX60DD056659 |
| AMEX60DDU001028776 | LOC114645960[nr] |
| AMEX60DD019450 | PRRC2A |
| AMEX60DD031540 | LOC102885758[nr] |
| AMEX60DDU001002037 | GSONMT00027580001[nr]\|LOC340211[hs] |
| AMEX60DD053885 | AAES_112175[nr]\|TTC36[hs] |
| AMEX60DDU001016243 | AMEX60DDU001016243 |
| AMEX60DDU001002556 | AMEX60DDU001002556 |
| AMEX60DD024218 | UBA7[nr]\|UBA1[hs] |
| AMEX60DDU001002015 | AMEX60DDU001002015 |
| AMEX60DD028164 | MFAP4 |
| AMEX60DD003894 | LOXL1 |
| AMEX60DD030130 | RPS14.L[nr]\|RPS14[hs] |
| AMEX60DDU001004406 | AMEX60DDU001004406 |
| AMEX60DDU001037011 | LOC112547415[nr] |
| AMEX60DDU001024654 | ROHU_000406[nr] |
| AMEX60DD012980 | LOC115078887[nr]\|B3GNT6[hs] |
| AMEX60DD034669 | LOC115094349[nr]\|ZNF583[hs] |
| AMEX60DD029847 | RACGAP1 |
| AMEX60DDU001031649 | LOC106733090[nr] |
| AMEX60DD013342 | VAMP2 |
| AMEX60DD038364 | AMEX60DD038364 |
| AMEX60DD035766 | SNAP25 |
| AMEX60DDU001003101 | SMC1B[nr] |
| AMEX60DD051142 | AMEX60DD051142 |
| AMEX60DD007944 | AMEX60DD007944 |
| AMEX60DD051352 | LOC102360064[nr]\|TNFRSF14[hs] |
| AMEX60DD024243 | LOC115090489[nr]\|APEH[hs] |
| AMEX60DDU001027607 | AMEX60DDU001027607 |
| AMEX60DD032441 | ZNF572.L[nr] |
| AMEX60DD041007 | ZNF300[nr]\|ZNF268[hs] |

| | |
|---|---|
| AMEX60DDU001019253 | AMEX60DDU001019253 |
| AMEX60DDU001038908 | AMEX60DDU001038908 |
| AMEX60DD036680 | LOC114789635[nr] |
| AMEX60DDU001017152 | AMEX60DDU001017152 |
| AMEX60DDU001023918 | AMEX60DDU001023918 |
| AMEX60DDU001027926 | AMEX60DDU001027926 |
| AMEX60DD051339 | AMEX60DD051339 |
| AMEX60DDU001031977 | AMEX60DDU001031977 |
| AMEX60DDU001022289 | AMEX60DDU001022289 |
| AMEX60DDU001033004 | LOC107982642[nr] |
| AMEX60DDU001020201 | LOC103164789[nr] |
| AMEX60DDU001034582 | AMEX60DDU001034582 |
| AMEX60DD020933 | DR999_PMT06430[nr]\|GGA2[hs] |
| AMEX60DDU001000681 | PARPI_0008722[nr]\|RTL1[hs] |
| AMEX60DD005440 | RTL1[hs] |
| AMEX60DD055245 | SLC39A10 |
| AMEX60DD042806 | LOC103804210[nr]\|LVRN[hs] |
| AMEX60DD052098 | EFHD2 |
| AMEX60DD012412 | LOC114789635[nr]\|ZNF420[hs] |
| AMEX60DDU001022091 | LOC102461666[nr] |
| AMEX60DD003501 | ARRDC4 |
| AMEX60DD043270 | AMEX60DD043270 |
| AMEX60DDU001016481 | AMEX60DDU001016481 |
| AMEX60DD043821 | EXOSC3 |
| AMEX60DDU001040044 | AMEX60DDU001040044 |
| AMEX60DDU001026024 | AMEX60DDU001026024 |
| AMEX60DDU001030983 | LOC101952642[nr]\|CD69[hs] |
| AMEX60DDU001039173 | AMEX60DDU001039173 |
| AMEX60DDU001016082 | LOC102351810[nr]\|HARBI1[hs] |
| AMEX60DDU001041339 | AMEX60DDU001041339 |
| AMEX60DDU001002046 | KLHDC9 |
| AMEX60DD022540 | SHROOM4 |
| AMEX60DD022488 | AMEX60DD022488 |
| AMEX60DD006429 | AMEX60DD006429 |
| AMEX60DD049879 | LOC108710084[nr]\|ART5[hs] |
| AMEX60DD012338 | AMEX60DD012338 |
| AMEX60DD017213 | USP10 |
| AMEX60DD052340 | SPEN |
| AMEX60DDU001039169 | IFI44L[nr] |
| AMEX60DD014732 | LOC115457464[nr]\|ONECUT1[hs] |
| AMEX60DDU001030760 | LOC112844208[nr] |
| AMEX60DDU001001255 | AMEX60DDU001001255 |
| AMEX60DDU001034149 | AMEX60DDU001034149 |
| AMEX60DDU001005941 | LOC496091[nr]\|RTL1[hs] |
| AMEX60DD023754 | PDE12 |

| | |
|---|---|
| AMEX60DD020590 | SMG1 |
| AMEX60DDU001022982 | AMEX60DDU001022982 |
| AMEX60DD008799 | AMEX60DD008799 |
| AMEX60DD010661 | AMEX60DD010661 |
| AMEX60DDU001015844 | AMEX60DDU001015844 |
| AMEX60DDU001032119 | LOC111559200[nr] |
| AMEX60DD035791 | AMEX60DD035791 |
| AMEX60DD048810 | AMEX60DD048810 |
| AMEX60DD030647 | TEKT3 |
| AMEX60DD041153 | AMEX60DD041153 |
| AMEX60DDU001024772 | AMEX60DDU001024772 |
| AMEX60DDU001030448 | AMEX60DDU001030448 |
| AMEX60DD016309 | AMEX60DD016309 |
| AMEX60DD041272 | ZNF35 |
| AMEX60DDU001016017 | TESPA1[nr] |
| AMEX60DDU001011500 | LOC112432775[nr] |
| AMEX60DD022370 | AMEX60DD022370 |
| AMEX60DD036583 | RPL7L1 |
| AMEX60DD034325 | EPM2A |
| AMEX60DD046674 | PCGF1 |
| AMEX60DD036841 | FOXO4 |
| AMEX60DDU001006247 | AMEX60DDU001006247 |
| AMEX60DD010020 | LOC115481774[nr]\|COQ10B[hs] |
| AMEX60DD006824 | MRPS35 |
| AMEX60DDU001018596 | AMEX60DDU001018596 |
| AMEX60DDU001042260 | LOC112545658[nr] |
| AMEX60DDU001028961 | AMEX60DDU001028961 |
| AMEX60DD055199 | NAB1 |
| AMEX60DDU001012768 | AMEX60DDU001012768 |
| AMEX60DDU001035289 | AMEX60DDU001035289 |
| AMEX60DD023827 | LOC115083494[nr]\|HARBI1[hs] |
| AMEX60DD024051 | LOC115083494[nr]\|HARBI1[hs] |
| AMEX60DD038293 | LOC115083494[nr]\|HARBI1[hs] |
| AMEX60DDU001007460 | LOC114569085[nr] |
| AMEX60DD021049 | CDK20 |
| AMEX60DD027453 | AMEX60DD027453 |
| AMEX60DDU001023122 | VMD2[nr] |
| AMEX60DD035019 | AMEX60DD035019 |
| AMEX60DD023696 | LOC110204175[nr]\|BICD1[hs] |
| AMEX60DD006010 | COL9A2 |
| AMEX60DD003840 | PPIB[hs] |
| AMEX60DDU001019415 | LOC108698892[nr]\|ERV3-2[hs] |
| AMEX60DD033454 | ELOVL5.L[nr]\|ELOVL5[hs] |
| AMEX60DDU001021109 | AMEX60DDU001021109 |
| AMEX60DDU001003174 | GNAO1[nr] |

| | |
|---|---|
| AMEX60DD012311 | AMEX60DD012311 |
| AMEX60DDU001016114 | AMEX60DDU001016114 |
| AMEX60DD031066 | TEFM[nr] |
| AMEX60DDU001032549 | AMEX60DDU001032549 |
| AMEX60DDU001026842 | LOC115426258[nr]\|HARBI1[hs] |
| AMEX60DDU001031680 | LOC112543511[nr] |
| AMEX60DD041847 | AMEX60DD041847 |
| AMEX60DDU001016333 | AMEX60DDU001016333 |
| AMEX60DD047373 | AMEX60DD047373 |
| AMEX60DD036675 | PRDM9 |
| AMEX60DDU001022156 | AMEX60DDU001022156 |
| AMEX60DD015781 | LOC115080633[nr]\|KCTD1[hs] |
| AMEX60DD031672 | PGLYRP2 |
| AMEX60DDU001041093 | IP6K3[nr] |
| AMEX60DDU001037618 | AMEX60DDU001037618 |
| AMEX60DD047977 | CDKL5 |
| AMEX60DDU001041723 | AMEX60DDU001041723 |
| AMEX60DD023136 | PBRM1 |
| AMEX60DD033960 | D9C73_028124[nr] |
| AMEX60DD024943 | ATG2A |
| AMEX60DD045830 | DR999_PMT11393[nr]\|FGFBP1[hs] |
| AMEX60DDU001041504 | AMEX60DDU001041504 |
| AMEX60DD050950 | LOC115096644[nr]\|ENTPD8[hs] |
| AMEX60DDU001004228 | AMEX60DDU001004228 |
| AMEX60DDU001026405 | AMEX60DDU001026405 |
| AMEX60DD026524 | LOC115463705[nr]\|ZNF467[hs] |
| AMEX60DD026940 | CABLES2 |
| AMEX60DDU001015934 | AMEX60DDU001015934 |
| AMEX60DDU001029881 | AMEX60DDU001029881 |
| AMEX60DDU001026788 | AMEX60DDU001026788 |
| AMEX60DD015814 | LOC115094715[nr]\|ZNF551[hs] |
| AMEX60DDU001009252 | AMEX60DDU001009252 |
| AMEX60DDU001015159 | NOL11 |
| AMEX60DD044074 | CCSER1 |
| AMEX60DD014755 | CERS2 |
| AMEX60DDU001007634 | LOC112545447[nr] |
| AMEX60DDU001037080 | AMEX60DDU001037080 |
| AMEX60DDU001006846 | XELAEV_18022447MG[nr] |
| AMEX60DD019257 | FPGT |
| AMEX60DD017991 | AMEX60DD017991 |
| AMEX60DDU001001193 | AMEX60DDU001001193 |
| AMEX60DDU001033964 | AMEX60DDU001033964 |
| AMEX60DD042432 | FCHO2 |
| AMEX60DDU001019378 | AMEX60DDU001019378 |
| AMEX60DD044967 | ABCE1 |

| | |
| --- | --- |
| AMEX60DDU001021275 | UY3_10192[nr] |
| AMEX60DD000940 | LOC112060228[nr]\|ZP3[hs] |
| AMEX60DDU001041787 | AMEX60DDU001041787 |
| AMEX60DDU001011338 | AMEX60DDU001011338 |
| AMEX60DDU001000920 | AMEX60DDU001000920 |
| AMEX60DDU001000225 | LOC108696787[nr]\|AP2A1[hs] |
| AMEX60DD050207 | AMEX60DD050207 |
| AMEX60DD036339 | AMEX60DD036339 |
| AMEX60DD038040 | LOC100077800[nr]\|DPY19L1[hs] |
| AMEX60DDU001020119 | AMEX60DDU001020119 |
| AMEX60DDU001014749 | AMEX60DDU001014749 |
| AMEX60DDU001014116 | AMEX60DDU001014116 |
| AMEX60DDU001016187 | AMEX60DDU001016187 |
| AMEX60DDU001031353 | AMEX60DDU001031353 |
| AMEX60DDU001038053 | AMEX60DDU001038053 |
| AMEX60DDU001029518 | AMEX60DDU001029518 |
| AMEX60DDU001027643 | AMEX60DDU001027643 |
| AMEX60DDU001030254 | DUI87_17864[nr] |
| AMEX60DDU001001401 | LOC115080906[nr] |
| AMEX60DDU001030073 | AMEX60DDU001030073 |
| AMEX60DD032352 | AMEX60DD032352 |
| AMEX60DDU001002869 | AMEX60DDU001002869 |
| AMEX60DDU001023553 | UY3_10192[nr] |
| AMEX60DD025857 | AMEX60DD025857 |
| AMEX60DD003142 | AMEX60DD003142 |
| AMEX60DD036728 | AMEX60DD036728 |
| AMEX60DDU001037113 | AMEX60DDU001037113 |
| AMEX60DD031077 | RHBDL3 |
| AMEX60DD035635 | LOC104532606[nr]\|VPS54[hs] |
| AMEX60DD041342 | LOC115653568[nr] |
| AMEX60DD003716 | AMEX60DD003716 |
| AMEX60DDU001033686 | AMEX60DDU001033686 |
| AMEX60DD029566 | LOC115087651[nr]\|LRRC3[hs] |
| AMEX60DD001656 | AMEX60DD001656 |
| AMEX60DDU001036509 | AMEX60DDU001036509 |
| AMEX60DDU001006058 | AMEX60DDU001006058 |
| AMEX60DDU001024246 | AMEX60DDU001024246 |
| AMEX60DD054490 | LOC101951403[nr]\|ZNF343[hs] |
| AMEX60DDU001013251 | H355_000466[nr]\|MMD2[hs] |
| AMEX60DDU001016611 | AMEX60DDU001016611 |
| AMEX60DD004780 | TMEM41B |
| AMEX60DDU001038837 | AMEX60DDU001038837 |
| AMEX60DD041271 | LOC114763647[nr] |
| AMEX60DDU001033275 | LOC108698892[nr]\|ERV3-2[hs] |
| AMEX60DD034536 | AMEX60DD034536 |

| | |
|---|---|
| AMEX60DD027802 | DR999_PMT17323[nr]\|KIAA1191[hs] |
| AMEX60DD017406 | LOC115466453[nr] |
| AMEX60DDU001023100 | AMEX60DDU001023100 |
| AMEX60DDU001028495 | LOC114552212[nr] |
| AMEX60DDU001016816 | LOC112547415[nr] |
| AMEX60DDU001038503 | AMEX60DDU001038503 |
| AMEX60DD041030 | LOC114600167[nr]\|MFSD3[hs] |
| AMEX60DD002061 | LOC107115033[nr]\|SLC9A9[hs] |
| AMEX60DDU001022722 | AMEX60DDU001022722 |
| AMEX60DD018366 | LOC115099900[nr]\|FMO2[hs] |
| AMEX60DDU001040706 | AMEX60DDU001040706 |
| AMEX60DD035082 | LOC115464263[nr] |
| AMEX60DD045193 | AMEX60DD045193 |
| AMEX60DDU001015272 | AMEX60DDU001015272 |
| AMEX60DD056192 | DR999_PMT13983[nr]\|MAP3K2[hs] |
| AMEX60DD047039 | CREG1 |
| AMEX60DD020931 | COG7 |
| AMEX60DD041850 | N/A |
| AMEX60DDU001022580 | AMEX60DDU001022580 |
| AMEX60DD013528 | DR999_PMT10697[nr] |
| AMEX60DD034387 | ADAT2 |
| AMEX60DD008535 | AMEX60DD008535 |
| AMEX60DDU001040822 | AMEX60DDU001040822 |
| AMEX60DD043587 | GSR |
| AMEX60DD025904 | B9D1 |
| AMEX60DD003565 | AMEX60DD003565 |
| AMEX60DDU001032274 | AMEX60DDU001032274 |
| AMEX60DD035111 | TUBE1.L[nr]\|TUBE1[hs] |
| AMEX60DDU001018275 | AMEX60DDU001018275 |
| AMEX60DD027644 | RIMS4[hs] |
| AMEX60DDU001026566 | LOC112543511[nr] |
| AMEX60DDU001017510 | LOC106555376[nr] |
| AMEX60DD004789 | SWAP70 |
| AMEX60DD004005 | LOC115075497[nr] |
| AMEX60DD012570 | SPEN[nr] |
| AMEX60DDU001007252 | AMEX60DDU001007252 |
| AMEX60DD039507 | NPC1[nr] |
| AMEX60DD046829 | AMEX60DD046829 |
| AMEX60DD024763 | N/A |
| AMEX60DD027954 | RNF25 |
| AMEX60DDU001010824 | AMEX60DDU001010824 |
| AMEX60DDU001040721 | AMEX60DDU001040721 |
| AMEX60DD028342 | KCTD13 |
| AMEX60DDU001015646 | LOC112844208[nr] |
| AMEX60DDU001009222 | AMEX60DDU001009222 |

| | |
|---|---|
| AMEX60DDU001031222 | CR1-3[nr] |
| AMEX60DD006028 | TINAGL1 |
| AMEX60DD051365 | PRDM16 |
| AMEX60DDU001041260 | AMEX60DDU001041260 |
| AMEX60DDU001015906 | AMEX60DDU001015906 |
| AMEX60DDU001010007 | AMEX60DDU001010007 |
| AMEX60DD025221 | RTN3 |
| AMEX60DDU001019395 | LOC106594385[nr]\|HCG_1782854[hs] |
| AMEX60DD050722 | WDR5 |
| AMEX60DDU001019614 | GNAO1[nr] |
| AMEX60DD034804 | AMEX60DD034804 |
| AMEX60DDU001011642 | SRRM1 |
| AMEX60DD013130 | LOC100557446[nr]\|ALOXE3[hs] |
| AMEX60DD012193 | AP4S1 |
| AMEX60DD044269 | AMEX60DD044269 |
| AMEX60DD045102 | LOC115461641[nr] |
| AMEX60DDU001028092 | AMEX60DDU001028092 |
| AMEX60DD021134 | AB205_0124770[nr]\|IMP4[hs] |
| AMEX60DDU001037657 | LOC102444972[nr] |
| AMEX60DD046312 | AMEX60DD046312 |
| AMEX60DDU001030679 | PARPI_0003154[nr] |
| AMEX60DDU001017310 | LOC112547415[nr] |
| AMEX60DD055302 | DUSP19 |
| AMEX60DD019038 | CTBS |
| AMEX60DDU001034066 | AMEX60DDU001034066 |
| AMEX60DD025563 | BCAP31.L[nr]\|BCAP31[hs] |
| AMEX60DDU001012823 | AMEX60DDU001012823 |
| AMEX60DDU001020155 | AMEX60DDU001020155 |
| AMEX60DDU001019908 | AMEX60DDU001019908 |
| AMEX60DDU001014340 | AMEX60DDU001014340 |
| AMEX60DD021908 | AMEX60DD021908 |
| AMEX60DDU001030320 | AMEX60DDU001030320 |
| AMEX60DDU001028590 | LOC112138399[nr] |
| AMEX60DD032050 | KRI1.L[nr]\|KRI1[hs] |
| AMEX60DDU001033271 | AMEX60DDU001033271 |
| AMEX60DDU001025718 | AMEX60DDU001025718 |
| AMEX60DD030350 | LOC115656428[nr]\|DLC1[hs] |
| AMEX60DDU001023085 | AMEX60DDU001023085 |
| AMEX60DDU001039584 | AMEX60DDU001039584 |
| AMEX60DDU001007797 | AMEX60DDU001007797 |
| AMEX60DDU001009158 | AMEX60DDU001009158 |
| AMEX60DD043942 | ZBTB5 |
| AMEX60DD015583 | LOC115471220[nr]\|CTRB2[hs] |
| AMEX60DDU001036196 | AMEX60DDU001036196 |
| AMEX60DDU001025529 | LOC102461666[nr] |

| | |
|---|---|
| AMEX60DD041759 | AMEX60DD041759 |
| AMEX60DD034052 | AFG1L |
| AMEX60DD008366 | CHST11 |
| AMEX60DD006846 | AMEX60DD006846 |
| AMEX60DDU001028690 | AMEX60DDU001028690 |
| AMEX60DDU001021545 | AMEX60DDU001021545 |
| AMEX60DD054322 | MRPS17.L[nr]\|MRPS17[hs] |
| AMEX60DDU001019354 | AMEX60DDU001019354 |
| AMEX60DDU001010568 | LOC115458260[nr] |
| AMEX60DD005909 | EVA1B |
| AMEX60DDU001041533 | AMEX60DDU001041533 |
| AMEX60DDU001041650 | AMEX60DDU001041650 |
| AMEX60DD025064 | PCNX3 |
| AMEX60DDU001015169 | E1301_TTI022187[nr] |
| AMEX60DD010958 | AMEX60DD010958 |
| AMEX60DD045259 | MFAP3L |
| AMEX60DDU001001643 | AMEX60DDU001001643 |
| AMEX60DD003445 | CLPX |
| AMEX60DD037722 | LOC114443000[nr] |
| AMEX60DD036026 | AMEX60DD036026 |
| AMEX60DD031207 | LOC112545658[nr] |
| AMEX60DD044712 | PCDH18 |
| AMEX60DDU001022026 | AMEX60DDU001022026 |
| AMEX60DD030243 | LOC115079990[nr]\|PCDHGA6[hs] |
| AMEX60DD033416 | AMEX60DD033416 |
| AMEX60DD021448 | CLEC16A |
| AMEX60DD004476 | LOC102461666[nr] |
| AMEX60DDU001024905 | RTL1 |
| AMEX60DD022964 | AMEX60DD022964 |
| AMEX60DD056755 | AMEX60DD056755 |
| AMEX60DD045981 | LOC104522216[nr]\|HTT[hs] |
| AMEX60DDU001039275 | SETD5[nr] |
| AMEX60DD033865 | AMEX60DD033865 |
| AMEX60DDU001019319 | AMEX60DDU001019319 |
| AMEX60DD031600 | CYP4F22[hs] |
| AMEX60DDU001042017 | AMEX60DDU001042017 |
| AMEX60DD043348 | PTPRD |
| AMEX60DD028802 | DUI87_26602[nr]\|KCTD16[hs] |
| AMEX60DDU001001894 | AMEX60DDU001001894 |
| AMEX60DDU001021050 | AMEX60DDU001021050 |
| AMEX60DD006072 | AMEX60DD006072 |
| AMEX60DD054977 | TMEM237 |
| AMEX60DD030194 | AMEX60DD030194 |
| AMEX60DD029177 | ACO2.L[nr]\|ACO2[hs] |
| AMEX60DDU001002769 | LOC115408980[nr] |

| | |
|---|---|
| AMEX60DDU001024710 | LOC112547415[nr] |
| AMEX60DD048413 | RPL24 |
| AMEX60DD045409 | UFSP2 |
| AMEX60DD010779 | AMEX60DD010779 |
| AMEX60DDU001011583 | MMAB[nr] |
| AMEX60DD017032 | TANGO6 |
| AMEX60DDU001002897 | AMEX60DDU001002897 |
| AMEX60DDU001009625 | LLAP_18469[nr]\|GPR160[hs] |
| AMEX60DD002022 | LOC115383145[nr] |
| AMEX60DD037794 | A6R68_18456[nr]\|FRMPD3[hs] |
| AMEX60DD014606 | FBN3[nr]\|FBN2[hs] |
| AMEX60DDU001005026 | AMEX60DDU001005026 |
| AMEX60DDU001010843 | AMEX60DDU001010843 |
| AMEX60DD013531 | AMEX60DD013531 |
| AMEX60DD042795 | YTHDC2 |
| AMEX60DDU001031230 | LOC103305703[nr] |
| AMEX60DDU001025364 | AMEX60DDU001025364 |
| AMEX60DD003276 | AMEX60DD003276 |
| AMEX60DD031415 | AMEX60DD031415 |
| AMEX60DDU001002337 | AMEX60DDU001002337 |
| AMEX60DD004594 | FADS1 |
| AMEX60DDU001033037 | AMEX60DDU001033037 |
| AMEX60DD043106 | KCNV2 |
| AMEX60DD019429 | MESD |
| AMEX60DDU001034719 | AMEX60DDU001034719 |
| AMEX60DDU001002073 | OAZ1 |
| AMEX60DDU001024313 | AMEX60DDU001024313 |
| AMEX60DDU001011723 | AMEX60DDU001011723 |
| AMEX60DDU001022589 | AMEX60DDU001022589 |
| AMEX60DD002504 | AMEX60DD002504 |
| AMEX60DDU001041454 | AMEX60DDU001041454 |
| AMEX60DD046456 | LOC115461233[nr] |
| AMEX60DDU001014955 | AMEX60DDU001014955 |
| AMEX60DDU001023038 | LOC115381268[nr] |
| AMEX60DDU001028013 | AMEX60DDU001028013 |
| AMEX60DDU001017946 | AMEX60DDU001017946 |
| AMEX60DDU001040099 | AMEX60DDU001040099 |
| AMEX60DD004671 | HPS5 |
| AMEX60DDU001034601 | AMEX60DDU001034601 |
| AMEX60DD036273 | AMEX60DD036273 |
| AMEX60DDU001020382 | AMEX60DDU001020382 |
| AMEX60DD056525 | LOC114789697[nr]\|ZNF436[hs] |
| AMEX60DDU001025536 | N/A |
| AMEX60DD015001 | LOC115475357[nr] |
| AMEX60DD005755 | HNRNPR |

| | |
|---|---|
| AMEX60DDU001006003 | AMEX60DDU001006003 |
| AMEX60DD024230 | N337_13419[nr]\|RHOA[hs] |
| AMEX60DD056807 | LOC100619290[nr]\|ZFP2[hs] |
| AMEX60DDU001028065 | LOC101942723[nr] |
| AMEX60DDU001000932 | AMEX60DDU001000932 |
| AMEX60DDU001020860 | AMEX60DDU001020860 |
| AMEX60DD042587 | KIAA0825[nr] |
| AMEX60DDU001027547 | AMEX60DDU001027547 |
| AMEX60DDU001011274 | AMEX60DDU001011274 |
| AMEX60DDU001015295 | AMEX60DDU001015295 |
| AMEX60DD011912 | AAES_42715[nr] |
| AMEX60DDU001028807 | AMEX60DDU001028807 |
| AMEX60DD049400 | RDX |
| AMEX60DDU001009868 | AMEX60DDU001009868 |
| AMEX60DDU001026563 | LOC102461666[nr] |
| AMEX60DDU001004829 | AMEX60DDU001004829 |
| AMEX60DDU001030191 | LOC102461666[nr] |
| AMEX60DDU001008226 | PLEKHJ1 |
| AMEX60DDU001015953 | AMEX60DDU001015953 |
| AMEX60DD053350 | IKZF5 |
| AMEX60DDU001042058 | LOC114564313[nr]\|TMEM161B[hs] |
| AMEX60DDU001008118 | LOC115635630[nr] |
| AMEX60DDU001032124 | AMEX60DDU001032124 |
| AMEX60DDU001020977 | LOC115572203[nr] |
| AMEX60DDU001005471 | AMEX60DDU001005471 |
| AMEX60DDU001002002 | AMEX60DDU001002002 |
| AMEX60DDU001034357 | LOC106965298[nr] |
| AMEX60DD022671 | AMEX60DD022671 |
| AMEX60DDU001012647 | AMEX60DDU001012647 |
| AMEX60DD025526 | GNL3L.S[nr]\|GNL3L[hs] |
| AMEX60DDU001013417 | LOC106705729[nr] |
| AMEX60DDU001001669 | AMEX60DDU001001669 |
| AMEX60DD022336 | C1GALT1 |
| AMEX60DDU001014443 | D9C73_028124[nr] |
| AMEX60DDU001017732 | AMEX60DDU001017732 |
| AMEX60DDU001000162 | AMEX60DDU001000162 |
| AMEX60DDU001014900 | N300_12895[nr] |
| AMEX60DDU001009288 | PEG10[hs] |
| AMEX60DD020276 | NAA60 |
| AMEX60DDU001000543 | UY3_00081[nr] |
| AMEX60DD046250 | SIGLEC1 |
| AMEX60DD043749 | AMEX60DD043749 |
| AMEX60DDU001032826 | LOC108800739[nr] |
| AMEX60DD042678 | LOC114606100[nr] |
| AMEX60DDU001006609 | AMEX60DDU001006609 |

| | |
|---|---|
| AMEX60DDU001004597 | LOC107575093[nr] |
| AMEX60DD026088 | LOC106562237[nr] |
| AMEX60DD029613 | AVIL |
| AMEX60DDU001004316 | AMEX60DDU001004316 |
| AMEX60DD046464 | AMEX60DD046464 |
| AMEX60DDU001034949 | AMEX60DDU001034949 |
| AMEX60DDU001028754 | AMEX60DDU001028754 |
| AMEX60DDU001002344 | AMEX60DDU001002344 |
| AMEX60DDU001003916 | AMEX60DDU001003916 |
| AMEX60DD011890 | SRSF5 |
| AMEX60DDU001035912 | AMEX60DDU001035912 |
| AMEX60DDU001004264 | LOC102461666[nr] |
| AMEX60DD034643 | SMLR1 |
| AMEX60DD041287 | LOC104643320[nr]\|ZNF501[hs] |
| AMEX60DD029429 | VDR |
| AMEX60DDU001000869 | AMEX60DDU001000869 |
| AMEX60DD039383 | STXBP6 |
| AMEX60DDU001013443 | LOC106702273[nr]\|ENV[hs] |
| AMEX60DDU001018031 | AMEX60DDU001018031 |
| AMEX60DD047661 | MID1IP1 |
| AMEX60DD001650 | MCCC1[nr] |
| AMEX60DDU001008076 | AMEX60DDU001008076 |
| AMEX60DD008103 | ASB13 |
| AMEX60DD025764 | ARPC1B |
| AMEX60DDU001000868 | AMEX60DDU001000868 |
| AMEX60DD049345 | SAP18 |
| AMEX60DD001020 | IQCD |
| AMEX60DDU001026988 | AMEX60DDU001026988 |
| AMEX60DDU001006206 | AMEX60DDU001006206 |
| AMEX60DD003612 | SPPL2A |
| AMEX60DD026548 | ZGC:153867[nr]\|MYL6[hs] |
| AMEX60DDU001029817 | LOC102795944[nr]\|ZBED9[hs] |
| AMEX60DDU001011975 | AMEX60DDU001011975 |
| AMEX60DDU001035781 | AMEX60DDU001035781 |
| AMEX60DDU001031974 | AMEX60DDU001031974 |
| AMEX60DD005920 | BN2614_LOCUS3[nr]\|TRAPPC3[hs] |
| AMEX60DDU001027154 | SMIM28[hs] |
| AMEX60DD037864 | ELF4 |
| AMEX60DD012192 | STRN3 |
| AMEX60DDU001008738 | AMEX60DDU001008738 |
| AMEX60DDU001031976 | FQN60_006510[nr] |
| AMEX60DD025363 | DMAC1[hs] |
| AMEX60DD009555 | AMEX60DD009555 |
| AMEX60DDU001002256 | AMEX60DDU001002256 |
| AMEX60DDU001021458 | AMEX60DDU001021458 |

| | |
|---|---|
| AMEX60DD051344 | LOC115076794[nr]\|GRIK2[hs] |
| AMEX60DDU001022579 | AMEX60DDU001022579 |
| AMEX60DD000795 | FAM222A |
| AMEX60DDU001026107 | LOC115166400[nr] |
| AMEX60DD007008 | AGK |
| AMEX60DDU001035480 | AMEX60DDU001035480 |
| AMEX60DD042452 | MCCC2[nr]\|BDP1[hs] |
| AMEX60DD056524 | LOC114793592[nr] |
| AMEX60DDU001001206 | AMEX60DDU001001206 |
| AMEX60DDU001035951 | UY3_00202[nr] |
| AMEX60DD053869 | AB205_0199010[nr]\|RPS25P6[hs] |
| AMEX60DDU001030997 | LOC108717559[nr] |
| AMEX60DDU001002618 | AMEX60DDU001002618 |
| AMEX60DD036540 | PTK7 |
| AMEX60DD007599 | PPP1R11 |
| AMEX60DDU001005081 | AMEX60DDU001005081 |
| AMEX60DD047037 | RCSD1 |
| AMEX60DDU001006233 | AMEX60DDU001006233 |
| AMEX60DD033502 | ZNF451 |
| AMEX60DDU001019814 | AMEX60DDU001019814 |
| AMEX60DD045183 | FSTL5 |
| AMEX60DDU001032620 | AMEX60DDU001032620 |
| AMEX60DD050681 | INPP5E |
| AMEX60DD046025 | AMEX60DD046025 |
| AMEX60DDU001033214 | AMEX60DDU001033214 |
| AMEX60DD002002 | AMEX60DD002002 |
| AMEX60DD012598 | LOC108928199[nr] |
| AMEX60DD016983 | DPX16_21124[nr] |
| AMEX60DD007454 | CCDC71L |
| AMEX60DDU001007295 | AMEX60DDU001007295 |
| AMEX60DDU001013434 | AMEX60DDU001013434 |
| AMEX60DDU001005661 | AMEX60DDU001005661 |
| AMEX60DDU001017426 | AMEX60DDU001017426 |
| AMEX60DDU001021536 | AMEX60DDU001021536 |
| AMEX60DD042701 | LOC108713979[nr]\|LOC105373926[hs] |
| AMEX60DDU001012530 | D9C73_027807[nr]\|RTL1[hs] |
| AMEX60DDU001037611 | AMEX60DDU001037611 |
| AMEX60DDU001011581 | AMEX60DDU001011581 |
| AMEX60DD009894 | AMEX60DD009894 |
| AMEX60DD008807 | MAPK14[nr] |
| AMEX60DDU001038717 | AMEX60DDU001038717 |
| AMEX60DD034036 | PPIL6 |
| AMEX60DD037490 | AMEX60DD037490 |
| AMEX60DDU001015585 | AMEX60DDU001015585 |
| AMEX60DDU001038334 | AMEX60DDU001038334 |

| | |
| --- | --- |
| AMEX60DDU001016551 | AMEX60DDU001016551 |
| AMEX60DD036866 | SLC7A3 |
| AMEX60DDU001039245 | ROHU_007132[nr] |
| AMEX60DDU001037834 | LOC105357518[nr]\|LOC105373926[hs] |
| AMEX60DDU001022472 | ROHU_019343[nr]\|ENV[hs] |
| AMEX60DD055636 | FASTKD1 |
| AMEX60DD039929 | GDAP1.L[nr]\|GDAP1[hs] |
| AMEX60DDU001034954 | AMEX60DDU001034954 |
| AMEX60DD009119 | BTG2[nr]\|BTG1[hs] |
| AMEX60DDU001033906 | AMEX60DDU001033906 |
| AMEX60DD018705 | F13B.L[nr]\|F13B[hs] |
| AMEX60DD012126 | FMN1 |
| AMEX60DD001476 | AMEX60DD001476 |
| AMEX60DDU001025753 | AMEX60DDU001025753 |
| AMEX60DD022501 | AMEX60DD022501 |
| AMEX60DDU001025422 | LOC108710804[nr]\|HSD17B1[hs] |
| AMEX60DD056765 | AMEX60DD056765 |
| AMEX60DD039221 | AMEX60DD039221 |
| AMEX60DDU001033649 | AMEX60DDU001033649 |
| AMEX60DD050416 | MED27[nr] |
| AMEX60DDU001034838 | AMEX60DDU001034838 |
| AMEX60DD004624 | DDB1 |
| AMEX60DD005681 | AMEX60DD005681 |
| AMEX60DDU001005865 | LOC112544220[nr] |
| AMEX60DDU001021656 | AMEX60DDU001021656 |
| AMEX60DDU001026595 | AMEX60DDU001026595 |
| AMEX60DD040455 | AMEX60DD040455 |
| AMEX60DDU001035737 | AMEX60DDU001035737 |
| AMEX60DDU001010544 | AMEX60DDU001010544 |
| AMEX60DD049401 | ZC3H12C |
| AMEX60DDU001011120 | ELAVL4 |
| AMEX60DD050073 | AMEX60DD050073 |
| AMEX60DD055423 | LOC115094435[nr]\|ATIC[hs] |
| AMEX60DDU001019680 | D4764_11G0002650[nr]\|ZBED9[hs] |
| AMEX60DDU001032519 | AMEX60DDU001032519 |
| AMEX60DDU001021833 | AMEX60DDU001021833 |
| AMEX60DD020702 | AMEX60DD020702 |
| AMEX60DD022796 | RFTN1[nr] |
| AMEX60DDU001018115 | AMEX60DDU001018115 |
| AMEX60DD002012 | TRIP12 |
| AMEX60DD007223 | CENPQ[hs] |
| AMEX60DDU001040938 | AMEX60DDU001040938 |
| AMEX60DDU001026591 | LOC109257872[nr] |
| AMEX60DDU001033884 | LOC103307126[nr]\|TRIM27[hs] |
| AMEX60DD019140 | GLMN |

| | |
|---|---|
| AMEX60DD040980 | AMEX60DD040980 |
| AMEX60DDU001004883 | PARPI_0014716[nr] |
| AMEX60DDU001010082 | AMEX60DDU001010082 |
| AMEX60DD026654 | AMEX60DD026654 |
| AMEX60DDU001023695 | AMEX60DDU001023695 |
| AMEX60DDU001001096 | OAZ2 |
| AMEX60DD036567 | AMEX60DD036567 |
| AMEX60DDU001035361 | LOC114595149[nr]\|NAG13[hs] |
| AMEX60DDU001019080 | AMEX60DDU001019080 |
| AMEX60DDU001011430 | LOC107385082[nr] |
| AMEX60DD011791 | LOC116280854[nr] |
| AMEX60DD016179 | D9C73_024109[nr]\|COX6B1[hs] |
| AMEX60DD024448 | AMEX60DD024448 |
| AMEX60DDU001039589 | AMEX60DDU001039589 |
| AMEX60DDU001040635 | AMEX60DDU001040635 |
| AMEX60DD054923 | LOC113021573[nr] |
| AMEX60DDU001022530 | AMEX60DDU001022530 |
| AMEX60DD002778 | DR999_PMT08942[nr]\|COL6A5[hs] |
| AMEX60DDU001032896 | AMEX60DDU001032896 |
| AMEX60DD032595 | EMILIN1 |
| AMEX60DDU001018980 | AMEX60DDU001018980 |
| AMEX60DDU001030171 | AMEX60DDU001030171 |
| AMEX60DD016070 | HPN |
| AMEX60DDU001029227 | AMEX60DDU001029227 |
| AMEX60DD005495 | SRSF4 |
| AMEX60DD047683 | AMEX60DD047683 |
| AMEX60DDU001012200 | AMEX60DDU001012200 |
| AMEX60DDU001035139 | AMEX60DDU001035139 |
| AMEX60DD047877 | CARS2 |
| AMEX60DD012198 | LOC109378074[nr]\|HEATR5A[hs] |
| AMEX60DDU001028324 | AMEX60DDU001028324 |
| AMEX60DDU001019301 | CD226[nr] |
| AMEX60DDU001005956 | CLHC1.L[nr]\|CLHC1[hs] |
| AMEX60DD036795 | LOC115130707[nr] |
| AMEX60DD009172 | LOC115775625[nr] |
| AMEX60DD037910 | BLVRA |
| AMEX60DDU001011559 | AMEX60DDU001011559 |
| AMEX60DDU001008719 | AMEX60DDU001008719 |
| AMEX60DD017638 | AMEX60DD017638 |
| AMEX60DDU001038284 | CCDC57[nr] |
| AMEX60DDU001009135 | LOC112545447[nr] |
| AMEX60DDU001015074 | D9C73_028124[nr] |
| AMEX60DD050428 | TTF1 |
| AMEX60DD026249 | RPS2[nr] |
| AMEX60DD005253 | PEX16[nr] |

| | |
|---|---|
| AMEX60DD047895 | AMEX60DD047895 |
| AMEX60DDU001040045 | AMEX60DDU001040045 |
| AMEX60DDU001025806 | AMEX60DDU001025806 |
| AMEX60DD015082 | AMEX60DD015082 |
| AMEX60DDU001026960 | AMEX60DDU001026960 |
| AMEX60DD000933 | POLE |
| AMEX60DDU001017205 | CIB84_006855[nr]\|SRPRB[hs] |
| AMEX60DDU001000158 | AMEX60DDU001000158 |
| AMEX60DD037444 | AMEX60DD037444 |
| AMEX60DDU001000117 | AMEX60DDU001000117 |
| AMEX60DD008594 | LOC114595149[nr] |
| AMEX60DDU001014827 | AMEX60DDU001014827 |
| AMEX60DD026784 | PEX5 |
| AMEX60DD008635 | GPR37L1 |
| AMEX60DDU001031597 | AMEX60DDU001031597 |
| AMEX60DDU001039376 | AMEX60DDU001039376 |
| AMEX60DDU001020712 | LOC115088534[nr]\|HARBI1[hs] |
| AMEX60DDU001012730 | AMEX60DDU001012730 |
| AMEX60DDU001008529 | AMEX60DDU001008529 |
| AMEX60DD000722 | PTPN11[nr] |
| AMEX60DD025134 | LOC115090287[nr] |
| AMEX60DDU001008824 | LOC115076738[nr]\|COX17[hs] |
| AMEX60DDU001033809 | AMEX60DDU001033809 |
| AMEX60DDU001041637 | LOC106703295[nr] |
| AMEX60DD034626 | TARBP1 |
| AMEX60DD005819 | MYCBP.L[nr]\|MYCBP[hs] |
| AMEX60DDU001039857 | AMEX60DDU001039857 |
| AMEX60DD042072 | AMEX60DD042072 |
| AMEX60DD018458 | AMEX60DD018458 |
| AMEX60DDU001014056 | HGFAC[nr] |
| AMEX60DDU001040203 | AMEX60DDU001040203 |
| AMEX60DD032781 | FBXO16[nr] |
| AMEX60DDU001006909 | AMEX60DDU001006909 |
| AMEX60DDU001004776 | AMEX60DDU001004776 |
| AMEX60DDU001024909 | LOC112847795[nr] |
| AMEX60DD011693 | PPP4R3A |
| AMEX60DDU001034336 | LOC102444972[nr] |
| AMEX60DD038181 | SNRPD1 |
| AMEX60DDU001023993 | AMEX60DDU001023993 |
| AMEX60DD022901 | ZNF432[nr]\|ZNF268[hs] |
| AMEX60DD021580 | AMEX60DD021580 |
| AMEX60DDU001038048 | AMEX60DDU001038048 |
| AMEX60DD044222 | AMEX60DD044222 |
| AMEX60DDU001006209 | AMEX60DDU001006209 |
| AMEX60DD033184 | LOC115075634[nr] |

| | |
| --- | --- |
| AMEX60DDU001011652 | AB205_0134110[nr] |
| AMEX60DD000925 | LOC115073459[nr] |
| AMEX60DDU001037353 | AMEX60DDU001037353 |
| AMEX60DDU001021675 | AMEX60DDU001021675 |
| AMEX60DD030013 | ACVRL1 |
| AMEX60DDU001016493 | LOC112547415[nr] |
| AMEX60DD032710 | CCDC25 |
| AMEX60DDU001020667 | AMEX60DDU001020667 |
| AMEX60DD025051 | LOC110069898[nr]\|KAT5[hs] |
| AMEX60DD020423 | SPSB3 |
| AMEX60DDU001019290 | AMEX60DDU001019290 |
| AMEX60DD056299 | PARPI_0009075[nr] |
| AMEX60DDU001002169 | AMEX60DDU001002169 |
| AMEX60DD040053 | AMEX60DD040053 |
| AMEX60DD032320 | AMEX60DD032320 |
| AMEX60DD042735 | AMEX60DD042735 |
| AMEX60DDU001004090 | AMEX60DDU001004090 |
| AMEX60DD054160 | UBE2G1 |
| AMEX60DD004913 | DCDC1 |
| AMEX60DDU001032226 | DPX16_12030[nr] |
| AMEX60DD014674 | AMEX60DD014674 |
| AMEX60DD041795 | TCF4 |
| AMEX60DDU001036631 | LOC112547415[nr] |
| AMEX60DDU001009684 | AMEX60DDU001009684 |
| AMEX60DDU001035007 | AMEX60DDU001035007 |
| AMEX60DDU001025689 | AMEX60DDU001025689 |
| AMEX60DD037489 | GPC3 |
| AMEX60DDU001022863 | AMEX60DDU001022863 |
| AMEX60DD053850 | CBL |
| AMEX60DDU001006762 | AMEX60DDU001006762 |
| AMEX60DD013840 | LOC113941242[nr]\|FCHO1[hs] |
| AMEX60DD009662 | AMEX60DD009662 |
| AMEX60DD020886 | LCMT1[nr]\|LOC51628[hs] |
| AMEX60DDU001018375 | AMEX60DDU001018375 |
| AMEX60DD053019 | GSONMT00047382001[nr] |
| AMEX60DDU001007896 | AMEX60DDU001007896 |
| AMEX60DD049052 | LOC112111201[nr]\|LCP1[hs] |
| AMEX60DD052146 | HSPG2 |
| AMEX60DDU001010682 | LOC108704594[nr] |
| AMEX60DD000863 | AMEX60DD000863 |
| AMEX60DD023248 | AMEX60DD023248 |
| AMEX60DD052474 | AMEX60DD052474 |
| AMEX60DD056018 | AMEX60DD056018 |
| AMEX60DDU001013834 | LOC112543511[nr] |
| AMEX60DD011562 | LOC113651754[nr] |

| | |
| --- | --- |
| AMEX60DD009944 | D9C73_002574[nr]\|ACTG1[hs] |
| AMEX60DD041750 | LOC115462881[nr]\|TSPAN3[hs] |
| AMEX60DD041157 | ZNF300[nr]\|ZNF84[hs] |
| AMEX60DDU001004816 | IP6K3[nr] |
| AMEX60DDU001016113 | LOC112138718[nr] |
| AMEX60DDU001035883 | AMEX60DDU001035883 |
| AMEX60DD019205 | PRMT6[nr] |
| AMEX60DDU001037740 | AMEX60DDU001037740 |
| AMEX60DD014433 | AMEX60DD014433 |
| AMEX60DDU001033026 | AMEX60DDU001033026 |
| AMEX60DDU001039186 | AMEX60DDU001039186 |
| AMEX60DDU001032699 | AMEX60DDU001032699 |
| AMEX60DD001285 | AMEX60DD001285 |
| AMEX60DDU001021847 | AMEX60DDU001021847 |
| AMEX60DD022531 | PHKA1 |
| AMEX60DDU001008908 | AMEX60DDU001008908 |
| AMEX60DDU001038426 | AMEX60DDU001038426 |
| AMEX60DDU001021369 | AMEX60DDU001021369 |
| AMEX60DDU001029199 | AMEX60DDU001029199 |
| AMEX60DD049673 | AMEX60DD049673 |
| AMEX60DDU001038237 | AMEX60DDU001038237 |
| AMEX60DD029832 | N337_11780[nr]\|KRT5[hs] |
| AMEX60DD002744 | DR999_PMT18289[nr]\|SLC25A36[hs] |
| AMEX60DDU001036920 | LOC102461666[nr] |
| AMEX60DDU001010327 | GTF2H4 |
| AMEX60DDU001027242 | AMEX60DDU001027242 |
| AMEX60DD032179 | AMEX60DD032179 |
| AMEX60DDU001041047 | AMEX60DDU001041047 |
| AMEX60DD004434 | DUI87_22827[nr]\|CHID1[hs] |
| AMEX60DD034599 | AMEX60DD034599 |
| AMEX60DD000005 | AMEX60DD000005 |
| AMEX60DDU001018032 | AMEX60DDU001018032 |
| AMEX60DDU001038111 | AMEX60DDU001038111 |
| AMEX60DD015925 | LOC113425924[nr] |
| AMEX60DD013470 | SLC39A3 |
| AMEX60DD030548 | GAS7[nr] |
| AMEX60DDU001007063 | LOC112545658[nr] |
| AMEX60DDU001024467 | AMEX60DDU001024467 |
| AMEX60DDU001011720 | AMEX60DDU001011720 |
| AMEX60DDU001031096 | AMEX60DDU001031096 |
| AMEX60DDU001031731 | LOC115388170[nr] |
| AMEX60DDU001037986 | AMEX60DDU001037986 |
| AMEX60DD033749 | AMEX60DD033749 |
| AMEX60DD025561 | LOC107687935[nr] |
| AMEX60DDU001036640 | AMEX60DDU001036640 |

| | |
| --- | --- |
| AMEX60DDU001018978 | LOC115108706[nr] |
| AMEX60DDU001002211 | LOC108698892[nr]\|ERV3-2[hs] |
| AMEX60DDU001007610 | LOC115090287[nr] |
| AMEX60DDU001003189 | D9C73_028124[nr] |
| AMEX60DDU001032682 | AMEX60DDU001032682 |
| AMEX60DDU001040810 | AMEX60DDU001040810 |
| AMEX60DD045909 | WFS1 |
| AMEX60DD041738 | LIPG |
| AMEX60DD027112 | HELZ2[nr] |
| AMEX60DDU001013953 | AMEX60DDU001013953 |
| AMEX60DDU001029901 | AMEX60DDU001029901 |
| AMEX60DD003485 | AMEX60DD003485 |
| AMEX60DD030228 | DIAPH1 |
| AMEX60DDU001033123 | PARPI_0031951[nr] |
| AMEX60DDU001024217 | AMEX60DDU001024217 |
| AMEX60DD030828 | LOC114552212[nr]\|RNF157[hs] |
| AMEX60DDU001008311 | AMEX60DDU001008311 |
| AMEX60DD014452 | MOB3A |
| AMEX60DD001331 | LOC111571239[nr] |
| AMEX60DDU001025612 | AMEX60DDU001025612 |
| AMEX60DD015437 | PRMT7 |
| AMEX60DDU001017430 | AMEX60DDU001017430 |
| AMEX60DD015681 | ETV3 |
| AMEX60DD003466 | CHD2 |
| AMEX60DDU001032683 | LOC115395558[nr] |
| AMEX60DDU001002393 | LOC102461666[nr] |
| AMEX60DDU001001386 | AMEX60DDU001001386 |
| AMEX60DD017981 | LOC115476093[nr]\|ETHE1[hs] |
| AMEX60DDU001003879 | AMEX60DDU001003879 |
| AMEX60DD014991 | LOC108699649[nr] |
| AMEX60DDU001012580 | AMEX60DDU001012580 |
| AMEX60DD012998 | LOC109628827[nr]\|SLC25A35[hs] |
| AMEX60DDU001000161 | AMEX60DDU001000161 |
| AMEX60DD048838 | AMEX60DD048838 |
| AMEX60DD009601 | METTL17 |
| AMEX60DDU001031871 | AMEX60DDU001031871 |
| AMEX60DDU001032210 | AMEX60DDU001032210 |
| AMEX60DD001333 | AMEX60DD001333 |
| AMEX60DDU001019214 | AMEX60DDU001019214 |
| AMEX60DDU001008933 | AMEX60DDU001008933 |
| AMEX60DDU001018931 | AMEX60DDU001018931 |
| AMEX60DD035538 | AMEX60DD035538 |
| AMEX60DDU001010174 | AMEX60DDU001010174 |
| AMEX60DDU001006049 | AMEX60DDU001006049 |
| AMEX60DDU001002863 | DENND6B |

| | |
| --- | --- |
| AMEX60DD011447 | ENTPD5 |
| AMEX60DD038337 | BLOC1S5 |
| AMEX60DD004882 | AMEX60DD004882 |
| AMEX60DD050895 | AMEX60DD050895 |
| AMEX60DDU001013167 | AMEX60DDU001013167 |
| AMEX60DDU001013491 | D9C73_028124[nr] |
| AMEX60DDU001041972 | LOC111606787[nr]\|ENV[hs] |
| AMEX60DDU001002354 | SETX |
| AMEX60DDU001001391 | AMEX60DDU001001391 |
| AMEX60DD044389 | ECPAS |
| AMEX60DDU001008150 | AMEX60DDU001008150 |
| AMEX60DD018182 | AMEX60DD018182 |
| AMEX60DD023403 | AMEX60DD023403 |
| AMEX60DDU001029261 | AMEX60DDU001029261 |
| AMEX60DD056716 | LOC102940938[nr]\|ZNF3[hs] |
| AMEX60DDU001020640 | AMEX60DDU001020640 |
| AMEX60DD047740 | AMEX60DD047740 |
| AMEX60DD021604 | AMEX60DD021604 |
| AMEX60DDU001011083 | AMEX60DDU001011083 |
| AMEX60DD010893 | LOC104307440[nr] |
| AMEX60DD005720 | AMEX60DD005720 |
| AMEX60DD030171 | MGAT4B |
| AMEX60DDU001009329 | AMEX60DDU001009329 |
| AMEX60DDU001009844 | RNF213[nr] |
| AMEX60DDU001009667 | LOC102444972[nr] |
| AMEX60DDU001026645 | LOC112545658[nr] |
| AMEX60DD021815 | AMEX60DD021815 |
| AMEX60DDU001036100 | AMEX60DDU001036100 |
| AMEX60DDU001031411 | AMEX60DDU001031411 |
| AMEX60DDU001024660 | AMEX60DDU001024660 |
| AMEX60DD008749 | AMEX60DD008749 |
| AMEX60DDU001035016 | AMEX60DDU001035016 |
| AMEX60DDU001034248 | AMEX60DDU001034248 |
| AMEX60DD036915 | IGBP1[hs] |
| AMEX60DD039798 | AMEX60DD039798 |
| AMEX60DD055033 | PARD3B |
| AMEX60DD032591 | CGREF1 |
| AMEX60DDU001026130 | AMEX60DDU001026130 |
| AMEX60DDU001013403 | POL[nr] |
| AMEX60DD002485 | AMEX60DD002485 |
| AMEX60DDU001014918 | PLCXD3[hs] |
| AMEX60DD022089 | KLHL7 |
| AMEX60DD013645 | PALM |
| AMEX60DD035478 | DR999_PMT08329[nr]\|KIZ[hs] |
| AMEX60DD010345 | CASC3 |

| | |
| --- | --- |
| AMEX60DDU001019991 | AMEX60DDU001019991 |
| AMEX60DDU001032363 | AMEX60DDU001032363 |
| AMEX60DD013444 | LOC115457642[nr]\|PELP1[hs] |
| AMEX60DD011205 | LOC112972719[nr] |
| AMEX60DD056632 | LOC114789697[nr]\|ZNF180[hs] |
| AMEX60DD011751 | AMEX60DD011751 |
| AMEX60DD038390 | LOC115083337[nr]\|GMDS[hs] |
| AMEX60DD035957 | LRPPRC |
| AMEX60DD036840 | AMEX60DD036840 |
| AMEX60DDU001034505 | AMEX60DDU001034505 |
| AMEX60DD002380 | AMEX60DD002380 |
| AMEX60DD013664 | LOC115813185[nr]\|RNF126[hs] |
| AMEX60DD034554 | PHF10 |
| AMEX60DDU001040755 | AMEX60DDU001040755 |
| AMEX60DDU001034069 | AMEX60DDU001034069 |
| AMEX60DDU001001654 | AMEX60DDU001001654 |
| AMEX60DDU001020933 | AMEX60DDU001020933 |
| AMEX60DD055954 | CXCR4.S[nr]\|CXCR4[hs] |
| AMEX60DDU001019358 | LOC109048574[nr] |
| AMEX60DDU001016121 | D9C73_028124[nr] |
| AMEX60DD026237 | ROGDI |
| AMEX60DDU001020339 | AMEX60DDU001020339 |
| AMEX60DD015523 | CALB2 |
| AMEX60DDU001015972 | LOC115369806[nr] |
| AMEX60DD054222 | LOC115098155[nr]\|CCL5[hs] |
| AMEX60DDU001004583 | AMEX60DDU001004583 |
| AMEX60DDU001040892 | AMEX60DDU001040892 |
| AMEX60DD050220 | LOC114607328[nr]\|ZNF397[hs] |
| AMEX60DD028459 | PXMP4 |
| AMEX60DD014664 | LOC115081566[nr]\|CTXN1[hs] |
| AMEX60DDU001038754 | LOC102461666[nr] |
| AMEX60DDU001035984 | LOC106733090[nr] |
| AMEX60DDU001036854 | AMEX60DDU001036854 |
| AMEX60DD026058 | AMEX60DD026058 |
| AMEX60DD048294 | LOC111608691[nr] |
| AMEX60DD027427 | AMEX60DD027427 |
| AMEX60DD020815 | AMEX60DD020815 |
| AMEX60DDU001034200 | AMEX60DDU001034200 |
| AMEX60DDU001016803 | AMEX60DDU001016803 |
| AMEX60DDU001021284 | AMEX60DDU001021284 |
| AMEX60DDU001015085 | AMEX60DDU001015085 |
| AMEX60DD047371 | LTN1 |
| AMEX60DDU001005574 | LOC115118648[nr] |
| AMEX60DD014634 | LOC103198887[nr]\|ZNF79[hs] |
| AMEX60DDU001014998 | AMEX60DDU001014998 |

| | |
|---|---|
| AMEX60DD012490 | AMEX60DD012490 |
| AMEX60DD017579 | AMEX60DD017579 |
| AMEX60DDU001000614 | AMEX60DDU001000614 |
| AMEX60DD043982 | LOC108706787[nr]\|TMPRSS11E[hs] |
| AMEX60DD008850 | TRIM33[nr] |
| AMEX60DDU001026629 | AMEX60DDU001026629 |
| AMEX60DD004375 | ROHU_009882[nr] |
| AMEX60DD017893 | LOC115370421[nr] |
| AMEX60DDU001036518 | LOC115084588[nr] |
| AMEX60DD027444 | AMEX60DD027444 |
| AMEX60DD044680 | AMEX60DD044680 |
| AMEX60DDU001008327 | AMEX60DDU001008327 |
| AMEX60DDU001005348 | LOC106705729[nr] |
| AMEX60DDU001038560 | AMEX60DDU001038560 |
| AMEX60DDU001027690 | AMEX60DDU001027690 |
| AMEX60DDU001004860 | YBX1 |
| AMEX60DDU001031245 | AMEX60DDU001031245 |
| AMEX60DD020083 | LOC100551842[nr]\|PRDM9[hs] |
| AMEX60DDU001014003 | AMEX60DDU001014003 |
| AMEX60DD056425 | AMEX60DD056425 |
| AMEX60DD052686 | AMEX60DD052686 |
| AMEX60DD035249 | CDC42EP3 |
| AMEX60DD036869 | AMEX60DD036869 |
| AMEX60DD051579 | LOC115076878[nr]\|HES5[hs] |
| AMEX60DD029708 | LOC115465871[nr]\|RDH16[hs] |
| AMEX60DDU001009954 | LOC107575093[nr] |
| AMEX60DDU001036223 | AMEX60DDU001036223 |
| AMEX60DD009069 | MDM4 |
| AMEX60DDU001015876 | LOC108800739[nr] |
| AMEX60DDU001028529 | AMEX60DDU001028529 |
| AMEX60DDU001015763 | AMEX60DDU001015763 |
| AMEX60DDU001015903 | AMEX60DDU001015903 |
| AMEX60DD010721 | LOC115466278[nr]\|CCN4[hs] |
| AMEX60DD040049 | NBN |
| AMEX60DDU001019785 | AMEX60DDU001019785 |
| AMEX60DD045309 | GLRA3 |
| AMEX60DD033011 | AMEX60DD033011 |
| AMEX60DDU001001945 | LOC115472519[nr] |
| AMEX60DDU001018997 | AMEX60DDU001018997 |
| AMEX60DDU001032476 | AMEX60DDU001032476 |
| AMEX60DDU001031628 | AMEX60DDU001031628 |
| AMEX60DD022325 | RPA3 |
| AMEX60DD023896 | AMEX60DD023896 |
| AMEX60DD007477 | DLD[hs] |
| AMEX60DD041858 | NPR3.L[nr]\|NPR3[hs] |

| | |
| --- | --- |
| AMEX60DDU001033414 | AMEX60DDU001033414 |
| AMEX60DDU001041765 | AMEX60DDU001041765 |
| AMEX60DD035723 | AMEX60DD035723 |
| AMEX60DD046304 | ALMS1 |
| AMEX60DDU001030272 | LOC114595135[nr]\|ZNF729[hs] |
| AMEX60DD017730 | RBL2 |
| AMEX60DDU001018771 | LOC112547415[nr] |
| AMEX60DDU001036831 | LOC107575093[nr] |
| AMEX60DD023318 | AMEX60DD023318 |
| AMEX60DDU001010243 | LOC115381268[nr] |
| AMEX60DDU001027796 | AMEX60DDU001027796 |
| AMEX60DD052530 | PAPSS2 |
| AMEX60DDU001028881 | AMEX60DDU001028881 |
| AMEX60DD022996 | LOC102367929[nr]\|ZNF300[hs] |
| AMEX60DDU001017796 | AMEX60DDU001017796 |
| AMEX60DD041926 | NUP155 |
| AMEX60DDU001008404 | AMEX60DDU001008404 |
| AMEX60DDU001001146 | AMEX60DDU001001146 |
| AMEX60DDU001007409 | AMEX60DDU001007409 |
| AMEX60DDU001036906 | AMEX60DDU001036906 |
| AMEX60DDU001010958 | AMEX60DDU001010958 |
| AMEX60DD025457 | LOC115095150[nr]\|CERK[hs] |
| AMEX60DDU001010456 | LOC115370421[nr] |
| AMEX60DD000267 | DGCR2 |
| AMEX60DDU001015328 | AMEX60DDU001015328 |
| AMEX60DDU001024229 | AMEX60DDU001024229 |
| AMEX60DDU001016270 | AMEX60DDU001016270 |
| AMEX60DDU001008027 | AMEX60DDU001008027 |
| AMEX60DD026909 | TAF4[hs] |
| AMEX60DDU001021798 | AMEX60DDU001021798 |
| AMEX60DD049187 | ALG5[nr] |
| AMEX60DDU001023320 | AMEX60DDU001023320 |
| AMEX60DD029540 | AMEX60DD029540 |
| AMEX60DDU001017861 | AMEX60DDU001017861 |
| AMEX60DD046070 | MAEA |
| AMEX60DD006110 | HPCA[nr]\|HPCAL1[hs] |
| AMEX60DDU001006380 | AMEX60DDU001006380 |
| AMEX60DD025537 | AB205_0102320[nr]\|ALAS2[hs] |
| AMEX60DD022532 | CRADD |
| AMEX60DD010570 | LOC115080192[nr]\|TRIM39[hs] |
| AMEX60DD020303 | CORO7 |
| AMEX60DD025752 | LOC106705792[nr] |
| AMEX60DDU001009575 | LOC115572840[nr] |
| AMEX60DD026865 | AMEX60DD026865 |
| AMEX60DD041037 | LOC115481447[nr] |

| | |
|---|---|
| AMEX60DD050265 | CFAP157 |
| AMEX60DD055164 | COL5A2.S[nr]\|COL5A2[hs] |
| AMEX60DD035024 | AMEX60DD035024 |
| AMEX60DD020973 | USP11[nr] |
| AMEX60DDU001037673 | AMEX60DDU001037673 |
| AMEX60DDU001037732 | AMEX60DDU001037732 |
| AMEX60DDU001025098 | AMEX60DDU001025098 |
| AMEX60DD039945 | PEX2 |
| AMEX60DD025113 | AMEX60DD025113 |
| AMEX60DDU001035543 | AMEX60DDU001035543 |
| AMEX60DD029530 | AMEX60DD029530 |
| AMEX60DDU001019601 | AMEX60DDU001019601 |
| AMEX60DD039472 | MONAX_5E040552[nr] |
| AMEX60DDU001031683 | LOC102461666[nr] |
| AMEX60DDU001011580 | LOC115370421[nr] |
| AMEX60DD009276 | AMEX60DD009276 |
| AMEX60DDU001012135 | AMEX60DDU001012135 |
| AMEX60DD025060 | AMEX60DD025060 |
| AMEX60DDU001003235 | LOC101944505[nr] |
| AMEX60DD014830 | DR999_PMT10592[nr]\|SCNM1[hs] |
| AMEX60DD050243 | PARPI_0013959[nr] |
| AMEX60DD010562 | AMEX60DD010562 |
| AMEX60DD052632 | AMEX60DD052632 |
| AMEX60DDU001002945 | AMEX60DDU001002945 |
| AMEX60DD053213 | MGC116497[nr] |
| AMEX60DD036925 | AMEX60DD036925 |
| AMEX60DDU001007707 | AMEX60DDU001007707 |
| AMEX60DDU001030336 | AMEX60DDU001030336 |
| AMEX60DDU001027951 | AMEX60DDU001027951 |
| AMEX60DDU001009724 | AMEX60DDU001009724 |
| AMEX60DDU001012881 | AMEX60DDU001012881 |
| AMEX60DDU001030535 | AMEX60DDU001030535 |
| AMEX60DD048360 | TRMT10C |
| AMEX60DDU001015164 | LOC106098505[nr] |
| AMEX60DD024479 | LOC115072930[nr]\|OLFM4[hs] |
| AMEX60DD032789 | HMBOX1 |
| AMEX60DD029015 | HNRNPA0[nr]\|A0[hs] |
| AMEX60DD003453 | AMEX60DD003453 |
| AMEX60DD005254 | E1301_TTI006440[nr]\|LARGE1[hs] |
| AMEX60DD005056 | AMEX60DD005056 |
| AMEX60DDU001008424 | EOD39_19868[nr]\|CACNA1A[hs] |
| AMEX60DD037194 | XIAP[nr] |
| AMEX60DD039000 | BRD9 |
| AMEX60DDU001005799 | AMEX60DDU001005799 |
| AMEX60DD004813 | AMEX60DD004813 |

| | |
|---|---|
| AMEX60DD038180 | AMEX60DD038180 |
| AMEX60DD007404 | LOC114789635[nr]\|ZNF420[hs] |
| AMEX60DD056709 | LOC114789697[nr]\|ZNF585B[hs] |
| AMEX60DD030563 | AMEX60DD030563 |
| AMEX60DDU001018124 | UY3_00081[nr] |
| AMEX60DDU001038851 | AMEX60DDU001038851 |
| AMEX60DDU001030146 | BORCS5 |
| AMEX60DDU001028413 | AMEX60DDU001028413 |
| AMEX60DD044209 | MAD2L1 |
| AMEX60DD000025 | AMEX60DD000025 |
| AMEX60DD045586 | NFXL1 |
| AMEX60DD051507 | LOC115482572[nr]\|ALPL[hs] |
| AMEX60DDU001012750 | AMEX60DDU001012750 |
| AMEX60DDU001017323 | AMEX60DDU001017323 |
| AMEX60DDU001005216 | AMEX60DDU001005216 |
| AMEX60DD008551 | ADORA1 |
| AMEX60DDU001028256 | LOC106702022[nr]\|LOC105377641[hs] |
| AMEX60DD023305 | LOC115472329[nr]\|GPR22[hs] |
| AMEX60DD008925 | INKA2 |
| AMEX60DD017377 | LOC108804668[nr]\|AXIN2[hs] |
| AMEX60DD053671 | LOC115481769[nr]\|NNMT[hs] |
| AMEX60DDU001003266 | AMEX60DDU001003266 |
| AMEX60DD051133 | MTOR |
| AMEX60DDU001004747 | TMCO1 |
| AMEX60DDU001027209 | AMEX60DDU001027209 |
| AMEX60DDU001011716 | LOC115370421[nr] |
| AMEX60DD039690 | PCMTD1 |
| AMEX60DDU001021266 | LOC112545658[nr] |
| AMEX60DD030275 | IK |
| AMEX60DDU001007894 | LOC112545658[nr] |
| AMEX60DD056353 | AMEX60DD056353 |
| AMEX60DDU001006066 | AMEX60DDU001006066 |
| AMEX60DD040826 | DRC1[hs] |
| AMEX60DDU001033176 | AMEX60DDU001033176 |
| AMEX60DD033447 | LOC107113275[nr] |
| AMEX60DD050783 | MRRF |
| AMEX60DD044387 | AMEX60DD044387 |
| AMEX60DDU001034594 | AMEX60DDU001034594 |
| AMEX60DD040170 | MATN2 |
| AMEX60DDU001011334 | AMEX60DDU001011334 |
| AMEX60DD030046 | MED7 |
| AMEX60DDU001000698 | AMEX60DDU001000698 |
| AMEX60DD023699 | TKT |
| AMEX60DD026352 | AMEX60DD026352 |
| AMEX60DDU001006081 | AMEX60DDU001006081 |

| | |
|---|---|
| AMEX60DD021242 | AMEX60DD021242 |
| AMEX60DDU001026924 | AMEX60DDU001026924 |
| AMEX60DDU001008950 | AMEX60DDU001008950 |
| AMEX60DDU001005777 | AMEX60DDU001005777 |
| AMEX60DD026065 | AMEX60DD026065 |
| AMEX60DD050225 | NAIF1 |
| AMEX60DD019351 | DNAJC6 |
| AMEX60DD018017 | AMEX60DD018017 |
| AMEX60DD034448 | LOC112544205[nr] |
| AMEX60DDU001028760 | AMEX60DDU001028760 |
| AMEX60DD043745 | LOC108788189[nr] |
| AMEX60DDU001014502 | AMEX60DDU001014502 |
| AMEX60DD002286 | AMEX60DD002286 |
| AMEX60DD029684 | LIMA1 |
| AMEX60DD038987 | PARD6G |
| AMEX60DD051271 | MRPL20 |
| AMEX60DDU001005626 | LOC102462795[nr] |
| AMEX60DD049425 | LOC101940351[nr]\|NPAT[hs] |
| AMEX60DD020747 | SOX8 |
| AMEX60DDU001042144 | AMEX60DDU001042144 |
| AMEX60DDU001000558 | AMEX60DDU001000558 |
| AMEX60DD032319 | AMEX60DD032319 |
| AMEX60DDU001029597 | AMEX60DDU001029597 |
| AMEX60DDU001020765 | LOC111606787[nr]\|ENV[hs] |
| AMEX60DDU001016645 | LOC103282875[nr]\|RTL1[hs] |
| AMEX60DD002331 | LOC115478342[nr]\|EPHB1[hs] |
| AMEX60DDU001003503 | LOC115472519[nr] |
| AMEX60DDU001002118 | AMEX60DDU001002118 |
| AMEX60DD014628 | DR999_PMT19944[nr]\|APCS[hs] |
| AMEX60DDU001007425 | AMEX60DDU001007425 |
| AMEX60DDU001001045 | HSD17B12 |
| AMEX60DD029041 | EIF4EBP3 |
| AMEX60DD023382 | EEFSEC[nr] |
| AMEX60DD020637 | LOC115476124[nr]\|ACSM3[hs] |
| AMEX60DDU001022214 | AMEX60DDU001022214 |
| AMEX60DDU001015511 | AMEX60DDU001015511 |
| AMEX60DD015015 | C77668[nr]\|INTS3[hs] |
| AMEX60DDU001041278 | AMEX60DDU001041278 |
| AMEX60DD056443 | LOC101595982[nr]\|ZNF182[hs] |
| AMEX60DD056473 | LOC108803380[nr]\|ZNF84[hs] |
| AMEX60DDU001003221 | AMEX60DDU001003221 |
| AMEX60DD042437 | LOC104160914[nr] |
| AMEX60DDU001031703 | PARPI_0025466[nr] |
| AMEX60DD038436 | MYLIP[nr] |
| AMEX60DD040931 | AMEX60DD040931 |

| | |
| --- | --- |
| AMEX60DD009543 | AMEX60DD009543 |
| AMEX60DD022179 | LOC115371064[nr] |
| AMEX60DD037598 | SH3BGRL.L[nr] |
| AMEX60DDU001009015 | AMEX60DDU001009015 |
| AMEX60DD020826 | AMEX60DD020826 |
| AMEX60DD041697 | KATNAL2 |
| AMEX60DD054594 | AMEX60DD054594 |
| AMEX60DDU001012147 | LOC108711589[nr] |
| AMEX60DD024765 | LOC101935255[nr] |
| AMEX60DD020719 | AMEX60DD020719 |
| AMEX60DDU001030297 | AMEX60DDU001030297 |
| AMEX60DDU001035840 | AMEX60DDU001035840 |
| AMEX60DD046449 | RCG64318[nr]\|PRDM9[hs] |
| AMEX60DDU001011319 | AMEX60DDU001011319 |
| AMEX60DD039187 | AMEX60DD039187 |
| AMEX60DD040833 | DGAT1 |
| AMEX60DD026714 | AMEX60DD026714 |
| AMEX60DDU001019838 | AMEX60DDU001019838 |
| AMEX60DD046872 | TTF2 |
| AMEX60DD004189 | MRPS11 |
| AMEX60DDU001037785 | AMEX60DDU001037785 |
| AMEX60DD011211 | DDX24 |
| AMEX60DD010312 | ERBB2 |
| AMEX60DDU001035043 | AMEX60DDU001035043 |
| AMEX60DDU001003834 | LOC115081559[nr] |
| AMEX60DD051010 | LOC115096694[nr]\|DDR2[hs] |
| AMEX60DDU001017907 | AMEX60DDU001017907 |
| AMEX60DDU001006687 | AMEX60DDU001006687 |
| AMEX60DD055352 | LOC108701822[nr] |
| AMEX60DDU001016736 | AMEX60DDU001016736 |
| AMEX60DD018824 | S1PR1 |
| AMEX60DDU001017405 | AMEX60DDU001017405 |
| AMEX60DDU001020948 | AMEX60DDU001020948 |
| AMEX60DD049312 | SHISA2[hs] |
| AMEX60DD049905 | AMEX60DD049905 |
| AMEX60DDU001001601 | N300_12895[nr] |
| AMEX60DDU001020148 | AMEX60DDU001020148 |
| AMEX60DDU001003608 | AMEX60DDU001003608 |
| AMEX60DDU001028456 | AMEX60DDU001028456 |
| AMEX60DDU001030339 | GSONMT00047382001[nr] |
| AMEX60DDU001040101 | AMEX60DDU001040101 |
| AMEX60DD018024 | LOC115640447[nr] |
| AMEX60DDU001035985 | LOC104313965[nr]\|SLC25A13[hs] |
| AMEX60DD005914 | LOC115479922[nr] |
| AMEX60DD019190 | FAM102B |

| | |
|---|---|
| AMEX60DDU001011119 | LOC102461666[nr] |
| AMEX60DDU001010887 | AMEX60DDU001010887 |
| AMEX60DDU001030061 | DPX16_3403[nr] |
| AMEX60DD028922 | AMEX60DD028922 |
| AMEX60DDU001011612 | AMEX60DDU001011612 |
| AMEX60DD052208 | LOC107690203[nr]\|LRMDA[hs] |
| AMEX60DD035336 | LOC101014231[nr]\|CNST[hs] |
| AMEX60DDU001013207 | AMEX60DDU001013207 |
| AMEX60DD056350 | DNPEP[nr] |
| AMEX60DDU001038885 | AMEX60DDU001038885 |
| AMEX60DDU001015033 | AMEX60DDU001015033 |
| AMEX60DDU001036586 | LOC102461666[nr] |
| AMEX60DDU001020883 | LOC106733090[nr] |
| AMEX60DD032811 | LOC116219103[nr] |
| AMEX60DD052463 | RTKN2.L[nr]\|RTKN2[hs] |
| AMEX60DDU001020865 | PRDM9 |
| AMEX60DD001358 | MPHOSPH10 |
| AMEX60DD052363 | CPLANE2 |
| AMEX60DDU001011008 | LOC115088534[nr]\|HARBI1[hs] |
| AMEX60DDU001039316 | AMEX60DDU001039316 |
| AMEX60DDU001015663 | AMEX60DDU001015663 |
| AMEX60DD005442 | LOC104168720[nr] |
| AMEX60DDU001039569 | AMEX60DDU001039569 |
| AMEX60DD047370 | LOC104252956[nr]\|USP16[hs] |
| AMEX60DDU001013668 | AMEX60DDU001013668 |
| AMEX60DDU001040084 | LOC102461666[nr] |
| AMEX60DDU001001976 | AMEX60DDU001001976 |
| AMEX60DD041454 | AMEX60DD041454 |
| AMEX60DDU001005001 | L1TD1-LIKE[nr] |
| AMEX60DDU001021597 | AMEX60DDU001021597 |
| AMEX60DD052564 | LOC115083494[nr]\|HARBI1[hs] |
| AMEX60DDU001029539 | LOC115460730[nr] |
| AMEX60DD039877 | AMEX60DD039877 |
| AMEX60DDU001017133 | AMEX60DDU001017133 |
| AMEX60DDU001005702 | AMEX60DDU001005702 |
| AMEX60DD005955 | AMEX60DD005955 |
| AMEX60DDU001003821 | LOC109111278[nr] |
| AMEX60DDU001017960 | LOC101944505[nr] |
| AMEX60DDU001034018 | AMEX60DDU001034018 |
| AMEX60DDU001000255 | AMEX60DDU001000255 |
| AMEX60DD002108 | AMEX60DD002108 |
| AMEX60DDU001003897 | AMEX60DDU001003897 |
| AMEX60DDU001028026 | AMEX60DDU001028026 |
| AMEX60DDU001021036 | AMEX60DDU001021036 |
| AMEX60DDU001016534 | AMEX60DDU001016534 |

| | |
|---|---|
| AMEX60DDU001008644 | AMEX60DDU001008644 |
| AMEX60DD037575 | ITM2A |
| AMEX60DDU001003657 | LOC112545447[nr] |
| AMEX60DD003656 | TEX9 |
| AMEX60DD038794 | AMEX60DD038794 |
| AMEX60DDU001010334 | VARS2 |
| AMEX60DD040369 | AMEX60DD040369 |
| AMEX60DDU001017460 | AMEX60DDU001017460 |
| AMEX60DDU001010538 | AMEX60DDU001010538 |
| AMEX60DD008481 | AMEX60DD008481 |
| AMEX60DDU001006960 | AMEX60DDU001006960 |
| AMEX60DDU001014509 | AMEX60DDU001014509 |
| AMEX60DDU001039340 | AMEX60DDU001039340 |
| AMEX60DDU001014141 | AMEX60DDU001014141 |
| AMEX60DD012801 | ATP5MG |
| AMEX60DD047830 | AMEX60DD047830 |
| AMEX60DD007856 | LOC110070407[nr]\|ZNF420[hs] |
| AMEX60DD010483 | INVS |
| AMEX60DDU001009497 | NUDT5 |
| AMEX60DDU001002763 | AMEX60DDU001002763 |
| AMEX60DDU001006813 | AMEX60DDU001006813 |
| AMEX60DD046935 | AMEX60DD046935 |
| AMEX60DD050100 | APBB1[nr] |
| AMEX60DDU001037470 | AMEX60DDU001037470 |
| AMEX60DDU001041002 | AMEX60DDU001041002 |
| AMEX60DDU001036604 | AMEX60DDU001036604 |
| AMEX60DDU001007832 | AMEX60DDU001007832 |
| AMEX60DDU001003163 | NAP1L1.S[nr] |
| AMEX60DD015014 | NPR1 |
| AMEX60DDU001034209 | AMEX60DDU001034209 |
| AMEX60DDU001001933 | AMEX60DDU001001933 |
| AMEX60DDU001024042 | AMEX60DDU001024042 |
| AMEX60DD013820 | AMEX60DD013820 |
| AMEX60DD035257 | PLD5 |
| AMEX60DDU001033188 | AMEX60DDU001033188 |
| AMEX60DD013680 | AMEX60DD013680 |
| AMEX60DDU001020402 | AMEX60DDU001020402 |
| AMEX60DDU001019052 | AMEX60DDU001019052 |
| AMEX60DD039764 | SLC35A3 |
| AMEX60DD014516 | ADAMTS10[nr]\|ADAMTS6[hs] |
| AMEX60DD010009 | EZH1.L[nr]\|EZH1[hs] |
| AMEX60DD041201 | AMEX60DD041201 |
| AMEX60DDU001031471 | AMEX60DDU001031471 |
| AMEX60DD015058 | LOC106706345[nr] |
| AMEX60DDU001036992 | LOC112543511[nr] |

| | |
|---|---|
| AMEX60DDU001022593 | LOC112544220[nr] |
| AMEX60DD027185 | AMEX60DD027185 |
| AMEX60DDU001003366 | LOC115370421[nr] |
| AMEX60DD000467 | PRR14L |
| AMEX60DD047013 | IGSF11 |
| AMEX60DD028078 | AMEX60DD028078 |
| AMEX60DDU001025831 | AMEX60DDU001025831 |
| AMEX60DD052124 | LOC114595149[nr] |
| AMEX60DD019472 | AMEX60DD019472 |
| AMEX60DDU001030788 | AMEX60DDU001030788 |
| AMEX60DDU001029942 | E1301_TTI013651[nr] |
| AMEX60DD026345 | LOC115077990[nr] |
| AMEX60DD013410 | AMEX60DD013410 |
| AMEX60DD055742 | SCN2A[hs] |
| AMEX60DD000055 | FUGU_019069[nr]\|SCARB1[hs] |
| AMEX60DD040867 | LOC114199491[nr]\|ZNF84[hs] |
| AMEX60DD011200 | VIPAS39 |
| AMEX60DD018907 | AMEX60DD018907 |
| AMEX60DD032906 | LOC115467073[nr]\|CYP2J2[hs] |
| AMEX60DDU001028231 | LOC115090287[nr] |
| AMEX60DD007265 | NDUFV1 |
| AMEX60DD000106 | LOC115396492[nr] |
| AMEX60DD018923 | AMEX60DD018923 |
| AMEX60DD019061 | AMEX60DD019061 |
| AMEX60DD056605 | LOC114595149[nr] |
| AMEX60DD049836 | SLCO2B1[nr] |
| AMEX60DD014068 | RPL27 |
| AMEX60DD056173 | AMEX60DD056173 |
| AMEX60DD007009 | DENND11 |
| AMEX60DD027737 | IL17B |
| AMEX60DDU001004582 | AMEX60DDU001004582 |
| AMEX60DD000624 | BCL7A |
| AMEX60DDU001004113 | LOC112546943[nr] |
| AMEX60DDU001031961 | AMEX60DDU001031961 |
| AMEX60DDU001030164 | AMEX60DDU001030164 |
| AMEX60DDU001037955 | AMEX60DDU001037955 |
| AMEX60DDU001020260 | LOC102461666[nr] |
| AMEX60DD022436 | AMEX60DD022436 |
| AMEX60DDU001036587 | LOC112543511[nr] |
| AMEX60DD032940 | PLA2G7[nr] |
| AMEX60DD015365 | AMEX60DD015365 |
| AMEX60DD023251 | AMEX60DD023251 |
| AMEX60DDU001008214 | DOT1L |
| AMEX60DD012445 | ZNF585B[hs] |
| AMEX60DD009893 | AMEX60DD009893 |

| | |
|---|---|
| AMEX60DDU001023752 | AMEX60DDU001023752 |
| AMEX60DDU001028102 | AMEX60DDU001028102 |
| AMEX60DDU001012906 | AMEX60DDU001012906 |
| AMEX60DDU001023825 | LOC112547415[nr] |
| AMEX60DDU001033561 | AMEX60DDU001033561 |
| AMEX60DD029571 | MFSD5 |
| AMEX60DD047465 | AMEX60DD047465 |
| AMEX60DD040331 | EBAG9 |
| AMEX60DDU001010885 | LOC100130764[hs] |
| AMEX60DDU001002008 | AMEX60DDU001002008 |
| AMEX60DD027446 | LOC112111706[nr]\|PEDS1[hs] |
| AMEX60DD014016 | AMEX60DD014016 |
| AMEX60DD014042 | AMEX60DD014042 |
| AMEX60DD020494 | ARF5.L[nr]\|ARF1[hs] |
| AMEX60DDU001001437 | AMEX60DDU001001437 |
| AMEX60DDU001019580 | AMEX60DDU001019580 |
| AMEX60DDU001012526 | AMEX60DDU001012526 |
| AMEX60DDU001016396 | AMEX60DDU001016396 |
| AMEX60DDU001027544 | AMEX60DDU001027544 |
| AMEX60DD007359 | SMTNL1[nr]\|SMTN[hs] |
| AMEX60DDU001014422 | AMEX60DDU001014422 |
| AMEX60DD031876 | LOC114040349[nr]\|KEAP1[hs] |
| AMEX60DD050652 | C8H19ORF71[nr] |
| AMEX60DD020086 | LOC114789635[nr]\|ZNF658[hs] |
| AMEX60DDU001000083 | LOC115465793[nr]\|FEZ1[hs] |
| AMEX60DDU001023117 | AMEX60DDU001023117 |
| AMEX60DDU001022012 | AMEX60DDU001022012 |
| AMEX60DDU001030632 | AMEX60DDU001030632 |
| AMEX60DDU001009209 | AMEX60DDU001009209 |
| AMEX60DD049161 | PROSER1 |
| AMEX60DDU001036438 | AMEX60DDU001036438 |
| AMEX60DDU001018502 | AMEX60DDU001018502 |
| AMEX60DD030882 | LLGL2 |
| AMEX60DDU001032797 | LOC115388170[nr] |
| AMEX60DD054964 | NDUFB3[nr] |
| AMEX60DDU001028196 | AMEX60DDU001028196 |
| AMEX60DDU001017708 | AMEX60DDU001017708 |
| AMEX60DD051791 | AMEX60DD051791 |
| AMEX60DD022608 | AMEX60DD022608 |
| AMEX60DDU001035837 | AMEX60DDU001035837 |
| AMEX60DD042915 | LOC115370421[nr]\|CTXN3[hs] |
| AMEX60DD017477 | AV530_019847[nr] |
| AMEX60DD008525 | ADIPOR1 |
| AMEX60DD011115 | ARID4A |
| AMEX60DDU001001964 | D4764_16G0004760[nr] |

| | |
| --- | --- |
| AMEX60DDU001018728 | AMEX60DDU001018728 |
| AMEX60DDU001038308 | AMEX60DDU001038308 |
| AMEX60DDU001009965 | LOC115083722[nr]\|ZNF7[hs] |
| AMEX60DDU001014524 | AMEX60DDU001014524 |
| AMEX60DDU001013848 | AMEX60DDU001013848 |
| AMEX60DDU001003158 | AMEX60DDU001003158 |
| AMEX60DDU001021920 | LOC115096209[nr]\|HARBI1[hs] |
| AMEX60DDU001002343 | LOC112547415[nr] |
| AMEX60DD044606 | LINGO2 |
| AMEX60DDU001021312 | AMEX60DDU001021312 |
| AMEX60DD050101 | APBB1 |
| AMEX60DDU001002162 | AMEX60DDU001002162 |
| AMEX60DD002483 | UNC5D |
| AMEX60DD003182 | EOD39_13794[nr] |
| AMEX60DDU001005995 | AMEX60DDU001005995 |
| AMEX60DDU001029377 | AMEX60DDU001029377 |
| AMEX60DD050366 | ASS1[hs] |
| AMEX60DD020148 | LOC113431283[nr]\|ZNF180[hs] |
| AMEX60DDU001026866 | AMEX60DDU001026866 |
| AMEX60DD045047 | LOC109074991[nr]\|KLHDC3[hs] |
| AMEX60DD052498 | DR999_PMT04940[nr]\|IPMK[hs] |
| AMEX60DDU001007679 | LOC102461666[nr] |
| AMEX60DDU001009153 | AMEX60DDU001009153 |
| AMEX60DDU001019631 | LIN37[nr] |
| AMEX60DDU001040710 | AMEX60DDU001040710 |
| AMEX60DD010749 | AMEX60DD010749 |
| AMEX60DD031950 | PLPPR2 |
| AMEX60DD042501 | HAPLN1 |
| AMEX60DD000513 | AMEX60DD000513 |
| AMEX60DD012284 | AMEX60DD012284 |
| AMEX60DD002996 | AMEX60DD002996 |
| AMEX60DD050185 | AMEX60DD050185 |
| AMEX60DDU001006901 | LOC109045189[nr] |
| AMEX60DD040991 | AMEX60DD040991 |
| AMEX60DD001827 | MLF1 |
| AMEX60DDU001000302 | LOC115075634[nr] |
| AMEX60DDU001029045 | AMEX60DDU001029045 |
| AMEX60DD011907 | AMEX60DD011907 |
| AMEX60DD010682 | LOC115468190[nr]\|TRIM39[hs] |
| AMEX60DD029673 | ATF1 |
| AMEX60DDU001019008 | AMEX60DDU001019008 |
| AMEX60DD026785 | AMEX60DD026785 |
| AMEX60DDU001014709 | AMEX60DDU001014709 |
| AMEX60DD003104 | LOC115478596[nr] |
| AMEX60DD011337 | WDR25 |

| | |
| --- | --- |
| AMEX60DDU001041364 | LOC115580552[nr] |
| AMEX60DDU001006144 | AMEX60DDU001006144 |
| AMEX60DD021512 | FAM234A |
| AMEX60DD015074 | UY3_13263[nr] |
| AMEX60DDU001033880 | AMEX60DDU001033880 |
| AMEX60DD004142 | N/A |
| AMEX60DDU001001185 | AMEX60DDU001001185 |
| AMEX60DDU001034649 | XELAEV_18032079MG[nr] |
| AMEX60DD043646 | LOC115094265[nr]\|ZSCAN5A[hs] |
| AMEX60DDU001025602 | LOC106731654[nr] |
| AMEX60DDU001030231 | AMEX60DDU001030231 |
| AMEX60DDU001013924 | AMEX60DDU001013924 |
| AMEX60DDU001029923 | AMEX60DDU001029923 |
| AMEX60DDU001034553 | AMEX60DDU001034553 |
| AMEX60DDU001013740 | AMEX60DDU001013740 |
| AMEX60DDU001004395 | AMEX60DDU001004395 |
| AMEX60DDU001006993 | AMEX60DDU001006993 |
| AMEX60DD041268 | AMEX60DD041268 |
| AMEX60DD000699 | AMEX60DD000699 |
| AMEX60DD013547 | AMEX60DD013547 |
| AMEX60DDU001021214 | LOC115538254[nr] |
| AMEX60DDU001001883 | AMEX60DDU001001883 |
| AMEX60DDU001021858 | AB205_0020800[nr] |
| AMEX60DD017599 | E1301_TTI005140[nr] |
| AMEX60DD041913 | AMEX60DD041913 |
| AMEX60DDU001025337 | VMD2[nr] |
| AMEX60DD050777 | MORN5 |
| AMEX60DDU001039864 | AMEX60DDU001039864 |
| AMEX60DD041407 | LOC108803380[nr]\|ZNF84[hs] |
| AMEX60DDU001005668 | AMEX60DDU001005668 |
| AMEX60DD034034 | AMEX60DD034034 |
| AMEX60DDU001030621 | AMEX60DDU001030621 |
| AMEX60DDU001022513 | AMEX60DDU001022513 |
| AMEX60DDU001009949 | AMEX60DDU001009949 |
| AMEX60DD021762 | AMEX60DD021762 |
| AMEX60DDU001003296 | LOC108703992[nr] |
| AMEX60DD023652 | LOC107107220[nr]\|STIMATE[hs] |
| AMEX60DDU001032365 | DPX16_9931[nr] |
| AMEX60DD018963 | NEXN |
| AMEX60DDU001024268 | AMEX60DDU001024268 |
| AMEX60DD051506 | ECE1 |
| AMEX60DDU001032448 | ADCY10[nr] |
| AMEX60DD028447 | AMEX60DD028447 |
| AMEX60DD035109 | AMEX60DD035109 |
| AMEX60DD049163 | STOML3[nr]\|STOM[hs] |

| | |
|---|---|
| AMEX60DDU001018936 | AMEX60DDU001018936 |
| AMEX60DDU001021934 | AMEX60DDU001021934 |
| AMEX60DDU001006638 | AMEX60DDU001006638 |
| AMEX60DDU001009213 | Y1Q_0019588[nr] |
| AMEX60DD031061 | CRLF3 |
| AMEX60DDU001014712 | LOC110490146[nr]\|LOC105373926[hs] |
| AMEX60DDU001002799 | AMEX60DDU001002799 |
| AMEX60DDU001012148 | AMEX60DDU001012148 |
| AMEX60DD044945 | AMEX60DD044945 |
| AMEX60DDU001040501 | GSKIP[nr] |
| AMEX60DD038742 | PAPD7[nr] |
| AMEX60DDU001025130 | ADCY10[nr]\|RTL1[hs] |
| AMEX60DDU001020138 | ROHU_000406[nr] |
| AMEX60DD002145 | LOC115082694[nr]\|USP18[hs] |
| AMEX60DDU001031396 | AMEX60DDU001031396 |
| AMEX60DD008138 | AMEX60DD008138 |
| AMEX60DDU001031899 | AMEX60DDU001031899 |
| AMEX60DDU001018224 | AMEX60DDU001018224 |
| AMEX60DDU001041781 | AMEX60DDU001041781 |
| AMEX60DD028588 | NCOA6 |
| AMEX60DD020144 | AMEX60DD020144 |
| AMEX60DD001123 | LOC104567827[nr]\|TAOK3[hs] |
| AMEX60DD008361 | ALDH1L2 |
| AMEX60DDU001018712 | AMEX60DDU001018712 |
| AMEX60DDU001016588 | LOC115088534[nr]\|HARBI1[hs] |
| AMEX60DDU001010507 | AMEX60DDU001010507 |
| AMEX60DD053915 | DR999_PMT15745[nr]\|CEP164[hs] |
| AMEX60DDU001038703 | AMEX60DDU001038703 |
| AMEX60DD001016 | AMEX60DD001016 |
| AMEX60DDU001037609 | AMEX60DDU001037609 |
| AMEX60DDU001012186 | AMEX60DDU001012186 |
| AMEX60DDU001019277 | ROHU_019343[nr] |
| AMEX60DDU001028160 | LOC111948367[nr] |
| AMEX60DDU001016739 | AMEX60DDU001016739 |
| AMEX60DDU001000733 | AMEX60DDU001000733 |
| AMEX60DD008065 | EXOC4 |
| AMEX60DDU001035050 | AMEX60DDU001035050 |
| AMEX60DD032438 | PARPI_0009050[nr] |
| AMEX60DDU001024152 | AMEX60DDU001024152 |
| AMEX60DD023716 | LOC104349073[nr]\|CACNA2D3[hs] |
| AMEX60DDU001016145 | AMEX60DDU001016145 |
| AMEX60DDU001040384 | AMEX60DDU001040384 |
| AMEX60DD010555 | LOC115468190[nr]\|TRIM39[hs] |
| AMEX60DD039397 | AMEX60DD039397 |
| AMEX60DDU001011142 | CCDC174 |

| | |
|---|---|
| AMEX60DD052715 | AMEX60DD052715 |
| AMEX60DD016823 | AMEX60DD016823 |
| AMEX60DDU001011244 | AMEX60DDU001011244 |
| AMEX60DD041110 | LOC115084946[nr]\|RPSA[hs] |
| AMEX60DDU001037945 | AMEX60DDU001037945 |
| AMEX60DD051574 | ZBTB48 |
| AMEX60DDU001030838 | AMEX60DDU001030838 |
| AMEX60DD042315 | SCAMP1 |
| AMEX60DDU001036293 | GSKIP[nr] |
| AMEX60DDU001017078 | AMEX60DDU001017078 |
| AMEX60DDU001004000 | LOC102461666[nr] |
| AMEX60DD032622 | DTNB |
| AMEX60DD034068 | SCML4 |
| AMEX60DDU001027818 | SCML4 |
| AMEX60DDU001024895 | AMEX60DDU001024895 |
| AMEX60DD046924 | TAF13 |
| AMEX60DDU001037601 | AMEX60DDU001037601 |
| AMEX60DD047565 | F5 |
| AMEX60DD040047 | SLC7A13[nr]\|SLC7A7[hs] |
| AMEX60DD046054 | AMEX60DD046054 |
| AMEX60DDU001009753 | AMEX60DDU001009753 |
| AMEX60DDU001003291 | LOC115088534[nr]\|HARBI1[hs] |
| AMEX60DD044192 | AMEX60DD044192 |
| AMEX60DD027210 | KIF3B |
| AMEX60DDU001041522 | LOC115083494[nr]\|HARBI1[hs] |
| AMEX60DD020624 | GPR139 |
| AMEX60DD028878 | P4HA2 |
| AMEX60DDU001041029 | AMEX60DDU001041029 |
| AMEX60DD029564 | AAAS |
| AMEX60DDU001017443 | AMEX60DDU001017443 |
| AMEX60DD041002 | AMEX60DD041002 |
| AMEX60DD012613 | AMEX60DD012613 |
| AMEX60DD022773 | EFHB |
| AMEX60DD021440 | RMI2 |
| AMEX60DD019281 | ANKRD13C |
| AMEX60DDU001041918 | AMEX60DDU001041918 |
| AMEX60DDU001004763 | LOC106703957[nr] |
| AMEX60DDU001005933 | AMEX60DDU001005933 |
| AMEX60DDU001031560 | GSONMT00006483001[nr] |
| AMEX60DDU001003922 | AMEX60DDU001003922 |
| AMEX60DDU001038006 | AMEX60DDU001038006 |
| AMEX60DD045945 | ABLIM2 |
| AMEX60DDU001032285 | AMEX60DDU001032285 |
| AMEX60DD019907 | AMEX60DD019907 |
| AMEX60DDU001029887 | AMEX60DDU001029887 |

| | |
|---|---|
| AMEX60DD003224 | PLAAT1 |
| AMEX60DD032380 | AMEX60DD032380 |
| AMEX60DD013495 | AMEX60DD013495 |
| AMEX60DDU001001680 | AMEX60DDU001001680 |
| AMEX60DD023337 | LLAP_15291[nr]\|PRKAR2B[hs] |
| AMEX60DDU001019664 | AMEX60DDU001019664 |
| AMEX60DDU001018175 | LOC112546540[nr] |
| AMEX60DD035052 | DR999_PMT15160[nr]\|GEMIN6[hs] |
| AMEX60DDU001027563 | LOC112545658[nr] |
| AMEX60DD018059 | LOC115075762[nr]\|ZNF574[hs] |
| AMEX60DDU001011851 | AMEX60DDU001011851 |
| AMEX60DD033947 | MDN1 |
| AMEX60DDU001022127 | LOC107983103[nr] |
| AMEX60DDU001004804 | AMEX60DDU001004804 |
| AMEX60DDU001028233 | XELAEV_18005457MG[nr] |
| AMEX60DDU001009862 | ALDH2 |
| AMEX60DD021993 | DNAH11[nr]\|SP4[hs] |
| AMEX60DD009972 | LOC102352866[nr]\|RAB18[hs] |
| AMEX60DD005441 | PEG10 |
| AMEX60DDU001035701 | AMEX60DDU001035701 |
| AMEX60DD036328 | LOC115648935[nr] |
| AMEX60DDU001025104 | PARPI_0020006[nr] |
| AMEX60DDU001034692 | LOC113426587[nr]\|PRDM9[hs] |
| AMEX60DD030082 | AMEX60DD030082 |
| AMEX60DD014842 | SCAMP3 |
| AMEX60DD028505 | MATN4.S[nr] |
| AMEX60DDU001008355 | AMEX60DDU001008355 |
| AMEX60DDU001041682 | LOC112547415[nr] |
| AMEX60DDU001023386 | LOC106706602[nr] |
| AMEX60DDU001008597 | LOC112545658[nr] |
| AMEX60DD019525 | LEXM[hs] |
| AMEX60DD003319 | DNTS_030562[nr] |
| AMEX60DD056112 | LOC115093516[nr] |
| AMEX60DD044825 | PLK4 |
| AMEX60DDU001021642 | AMEX60DDU001021642 |
| AMEX60DDU001028364 | LOC107982642[nr] |
| AMEX60DD033104 | LAPTM4A |
| AMEX60DD049306 | AMEX60DD049306 |
| AMEX60DDU001021566 | AMEX60DDU001021566 |
| AMEX60DD051694 | FAM149B1 |
| AMEX60DDU001014317 | AMEX60DDU001014317 |
| AMEX60DD037440 | AMEX60DD037440 |
| AMEX60DD022768 | KAT2B |
| AMEX60DDU001019165 | LOC112543511[nr] |
| AMEX60DD051420 | AMEX60DD051420 |

| | |
| --- | --- |
| AMEX60DDU001038190 | AMEX60DDU001038190 |
| AMEX60DDU001006319 | AMEX60DDU001006319 |
| AMEX60DD032343 | AMEX60DD032343 |
| AMEX60DD016483 | AMEX60DD016483 |
| AMEX60DD053935 | SIDT2 |
| AMEX60DDU001019969 | LOC115569969[nr] |
| AMEX60DDU001023745 | IP6K3[nr] |
| AMEX60DD003372 | CKMT1A[nr] |
| AMEX60DDU001007052 | LOC110438973[nr] |
| AMEX60DD022249 | VPS50 |
| AMEX60DD053360 | CPXM2 |
| AMEX60DD031195 | FAM20A |
| AMEX60DDU001020334 | AMEX60DDU001020334 |
| AMEX60DDU001016767 | AMEX60DDU001016767 |
| AMEX60DDU001032660 | AMEX60DDU001032660 |
| AMEX60DDU001008172 | AMEX60DDU001008172 |
| AMEX60DD017456 | AMEX60DD017456 |
| AMEX60DDU001001771 | LOC115088534[nr]\|HARBI1[hs] |
| AMEX60DDU001040311 | AMEX60DDU001040311 |
| AMEX60DD001563 | DR999_PMT05608[nr]\|RPL22L1[hs] |
| AMEX60DD013343 | AMEX60DD013343 |
| AMEX60DD034817 | LOC115458147[nr]\|ZNF25[hs] |
| AMEX60DD029351 | CDC42EP1 |
| AMEX60DDU001006423 | AMEX60DDU001006423 |
| AMEX60DD012781 | AMEX60DD012781 |
| AMEX60DDU001028876 | AMEX60DDU001028876 |
| AMEX60DD024505 | LOC115100714[nr]\|CYP2A13[hs] |
| AMEX60DD038351 | SLC22A23 |
| AMEX60DDU001007670 | LOC112543511[nr] |
| AMEX60DDU001031568 | AMEX60DDU001031568 |
| AMEX60DD042242 | PPWD1 |
| AMEX60DDU001025618 | AMEX60DDU001025618 |
| AMEX60DD004265 | GOLM2 |
| AMEX60DD022713 | CENPE |
| AMEX60DD024215 | RBM5 |
| AMEX60DDU001035711 | DPX16_23792[nr] |
| AMEX60DD027089 | LOC115088534[nr]\|HARBI1[hs] |
| AMEX60DD033446 | LOC103063825[nr] |
| AMEX60DD027732 | AMEX60DD027732 |
| AMEX60DDU001004273 | AMEX60DDU001004273 |
| AMEX60DD036133 | AMEX60DD036133 |
| AMEX60DDU001031912 | LOC112547415[nr] |
| AMEX60DD016786 | MUCL3[nr]\|PAQR6[hs] |
| AMEX60DD016237 | EMC10 |
| AMEX60DD051580 | LOC108783990[nr]\|HES5[hs] |

| | |
| --- | --- |
| AMEX60DDU001015902 | AMEX60DDU001015902 |
| AMEX60DD011192 | GSTZ1 |
| AMEX60DDU001040504 | LOC112543511[nr] |
| AMEX60DD001823 | LOC115479139[nr]\|RARRES1[hs] |
| AMEX60DD043760 | AMEX60DD043760 |
| AMEX60DD018847 | RTCA |
| AMEX60DDU001036856 | AMEX60DDU001036856 |
| AMEX60DDU001012231 | AMEX60DDU001012231 |
| AMEX60DD007253 | AMEX60DD007253 |
| AMEX60DDU001000905 | AMEX60DDU001000905 |
| AMEX60DDU001033681 | LOC106556402[nr] |
| AMEX60DDU001026295 | DPX16_9931[nr] |
| AMEX60DDU001001542 | LOC115462503[nr]\|ZNF182[hs] |
| AMEX60DDU001040244 | LOC113406115[nr]\|LOC105373926[hs] |
| AMEX60DDU001035084 | AMEX60DDU001035084 |
| AMEX60DDU001035879 | AMEX60DDU001035879 |
| AMEX60DD012922 | AMEX60DD012922 |
| AMEX60DDU001019656 | AMEX60DDU001019656 |
| AMEX60DD009899 | AMEX60DD009899 |
| AMEX60DDU001024992 | AMEX60DDU001024992 |
| AMEX60DDU001006138 | AMEX60DDU001006138 |
| AMEX60DD026568 | LOC101934508[nr]\|CLEC2B[hs] |
| AMEX60DD036812 | GJB1 |
| AMEX60DDU001017438 | LOC100936788[nr]\|ZNF189[hs] |
| AMEX60DDU001021700 | LOC111559199[nr] |
| AMEX60DD045418 | CYP4V2[hs] |
| AMEX60DD034194 | RWDD1 |
| AMEX60DD013468 | DIRAS1[nr]\|DIRAS2[hs] |
| AMEX60DD001959 | LOC115657461[nr]\|CPA3[hs] |
| AMEX60DDU001025841 | AMEX60DDU001025841 |
| AMEX60DDU001003606 | AMEX60DDU001003606 |
| AMEX60DD017717 | AMEX60DD017717 |
| AMEX60DDU001039730 | AMEX60DDU001039730 |
| AMEX60DD051989 | LOC115655503[nr]\|SYT15[hs] |
| AMEX60DD011288 | LOC108698692[nr]\|SLIRP[hs] |
| AMEX60DDU001004190 | LOC105357518[nr] |
| AMEX60DD051602 | DNAJC16 |
| AMEX60DDU001019171 | AMEX60DDU001019171 |
| AMEX60DD011574 | FBXO33 |
| AMEX60DDU001035805 | CLOA_32[nr] |
| AMEX60DDU001040449 | AMEX60DDU001040449 |
| AMEX60DD053137 | AMEX60DD053137 |
| AMEX60DD024130 | DOCK3 |
| AMEX60DDU001013293 | AMEX60DDU001013293 |
| AMEX60DD020238 | HMOX2 |

| | |
|---|---|
| AMEX60DD036476 | XPO5 |
| AMEX60DD037955 | AMEX60DD037955 |
| AMEX60DDU001014207 | AMEX60DDU001014207 |
| AMEX60DDU001015598 | UY3_10192[nr]\|KIAA1702[hs] |
| AMEX60DDU001014899 | AMEX60DDU001014899 |
| AMEX60DD005580 | SESN2 |
| AMEX60DDU001033679 | AMEX60DDU001033679 |
| AMEX60DD011034 | NUDT14 |
| AMEX60DDU001013598 | BBIP1[nr] |
| AMEX60DD042433 | N338_06967[nr]\|FCHO2[hs] |
| AMEX60DDU001002452 | AMEX60DDU001002452 |
| AMEX60DDU001041281 | CTNND1[nr] |
| AMEX60DD036392 | AMEX60DD036392 |
| AMEX60DDU001037061 | AMEX60DDU001037061 |
| AMEX60DDU001033204 | AMEX60DDU001033204 |
| AMEX60DD042914 | AMEX60DD042914 |
| AMEX60DDU001007032 | AMEX60DDU001007032 |
| AMEX60DDU001034718 | AMEX60DDU001034718 |
| AMEX60DD028522 | LOC115475687[nr]\|MTSS1[hs] |
| AMEX60DDU001042134 | AMEX60DDU001042134 |
| AMEX60DDU001001317 | AMEX60DDU001001317 |
| AMEX60DDU001033607 | LOC115787179[nr] |
| AMEX60DD004076 | AMEX60DD004076 |
| AMEX60DD014962 | NDUFA7 |
| AMEX60DDU001025333 | AMEX60DDU001025333 |
| AMEX60DD002950 | SFRP1 |
| AMEX60DDU001016218 | AMEX60DDU001016218 |
| AMEX60DD000698 | AMEX60DD000698 |
| AMEX60DD047508 | AMEX60DD047508 |
| AMEX60DD031936 | AMEX60DD031936 |
| AMEX60DD016910 | PEX19 |
| AMEX60DD049727 | TSKU |
| AMEX60DD016818 | GPATCH4.L[nr]\|GPATCH4[hs] |
| AMEX60DD008312 | AMEX60DD008312 |
| AMEX60DDU001001429 | AMEX60DDU001001429 |
| AMEX60DDU001039593 | AMEX60DDU001039593 |
| AMEX60DDU001004418 | AMEX60DDU001004418 |
| AMEX60DD033592 | AMEX60DD033592 |
| AMEX60DD041197 | ZNF300 |
| AMEX60DD041725 | CTIF |
| AMEX60DD035162 | SERAC1 |
| AMEX60DD027506 | ZSWIM1 |
| AMEX60DD023781 | AMEX60DD023781 |
| AMEX60DD026487 | ACTR8[nr]\|FLJ12934[hs] |
| AMEX60DDU001023280 | AMEX60DDU001023280 |

| | |
| --- | --- |
| AMEX60DD035894 | PPP1R21 |
| AMEX60DDU001005324 | AMEX60DDU001005324 |
| AMEX60DD014561 | AMEX60DD014561 |
| AMEX60DDU001001211 | AMEX60DDU001001211 |
| AMEX60DD006060 | NECTIN3 |
| AMEX60DD047156 | DV515_00003508[nr]\|DSCAM[hs] |
| AMEX60DDU001016975 | AMEX60DDU001016975 |
| AMEX60DD015542 | FCSK |
| AMEX60DDU001007961 | AMEX60DDU001007961 |
| AMEX60DD034100 | FABP7[nr] |
| AMEX60DDU001035683 | AMEX60DDU001035683 |
| AMEX60DDU001025611 | AMEX60DDU001025611 |
| AMEX60DD031516 | CCDC57 |
| AMEX60DD023713 | SELENOK |
| AMEX60DDU001040888 | AMEX60DDU001040888 |
| AMEX60DDU001001409 | AMEX60DDU001001409 |
| AMEX60DDU001003298 | AMEX60DDU001003298 |
| AMEX60DD043644 | FD754_024879[nr]\|LOC90346[hs] |
| AMEX60DDU001040113 | AMEX60DDU001040113 |
| AMEX60DDU001026310 | LOC104080559[nr]\|GRIK2[hs] |
| AMEX60DDU001001222 | AMEX60DDU001001222 |
| AMEX60DDU001010508 | IP6K3[nr] |
| AMEX60DDU001035372 | LOC113052382[nr]\|NYNRIN[hs] |
| AMEX60DD009134 | LOC115074464[nr]\|CHIA[hs] |
| AMEX60DDU001004942 | AMEX60DDU001004942 |
| AMEX60DDU001023857 | AMEX60DDU001023857 |
| AMEX60DD025720 | AMEX60DD025720 |
| AMEX60DD009130 | AMEX60DD009130 |
| AMEX60DDU001038911 | LOC102461666[nr] |
| AMEX60DDU001023849 | LOC115084588[nr] |
| AMEX60DD052531 | PAPSS2[nr] |
| AMEX60DD009173 | AMEX60DD009173 |
| AMEX60DDU001023238 | AMEX60DDU001023238 |
| AMEX60DDU001023671 | AMEX60DDU001023671 |
| AMEX60DDU001020893 | LOC108784099[nr]\|HARBI1[hs] |
| AMEX60DD031754 | AMEX60DD031754 |
| AMEX60DDU001003820 | AMEX60DDU001003820 |
| AMEX60DDU001014046 | AMEX60DDU001014046 |
| AMEX60DD002144 | LOC115478843[nr] |
| AMEX60DDU001038340 | AMEX60DDU001038340 |
| AMEX60DDU001024642 | E1301_TTI004283[nr] |
| AMEX60DDU001002570 | DPX16_1217[nr] |
| AMEX60DDU001024994 | AMEX60DDU001024994 |
| AMEX60DDU001037860 | AMEX60DDU001037860 |
| AMEX60DD021057 | LOC111150420[nr]\|PQBP1[hs] |

| | |
|---|---|
| AMEX60DD050922 | RABL6 |
| AMEX60DDU001004498 | AMEX60DDU001004498 |
| AMEX60DDU001023361 | LOC114552212[nr] |
| AMEX60DDU001019419 | AMEX60DDU001019419 |
| AMEX60DDU001029095 | AMEX60DDU001029095 |
| AMEX60DDU001011783 | AMEX60DDU001011783 |
| AMEX60DDU001019591 | POMGNT2 |
| AMEX60DDU001035975 | AMEX60DDU001035975 |
| AMEX60DD007291 | LOC115456639[nr] |
| AMEX60DDU001038583 | AMEX60DDU001038583 |
| AMEX60DDU001008672 | LOC115370421[nr] |
| AMEX60DDU001016875 | AMEX60DDU001016875 |
| AMEX60DD011566 | INO80 |
| AMEX60DDU001016697 | CR1-3[nr] |
| AMEX60DDU001015531 | AMEX60DDU001015531 |
| AMEX60DD013083 | AMEX60DD013083 |
| AMEX60DD025700 | AMEX60DD025700 |
| AMEX60DD040380 | LOC115470720[nr] |
| AMEX60DD036835 | LOC114595149[nr] |
| AMEX60DD016272 | LOC115466622[nr]\|CTSD[hs] |
| AMEX60DDU001000234 | AMEX60DDU001000234 |
| AMEX60DDU001001521 | AMEX60DDU001001521 |
| AMEX60DDU001028843 | AMEX60DDU001028843 |
| AMEX60DD054090 | MSI2S[nr]\|MSI2[hs] |
| AMEX60DD054463 | DTX2 |
| AMEX60DD040433 | NTAQ1 |
| AMEX60DDU001025519 | AMEX60DDU001025519 |
| AMEX60DD034666 | ERMARD |
| AMEX60DD005203 | PRDM11 |
| AMEX60DDU001005591 | AMEX60DDU001005591 |
| AMEX60DDU001020016 | AMEX60DDU001020016 |
| AMEX60DDU001013469 | AMEX60DDU001013469 |
| AMEX60DD053026 | SLK |
| AMEX60DD040405 | SNTB1 |
| AMEX60DD022343 | AMEX60DD022343 |
| AMEX60DDU001040206 | AMEX60DDU001040206 |
| AMEX60DDU001014033 | ROHU_008838[nr] |
| AMEX60DD051608 | P3H1 |
| AMEX60DDU001025025 | AMEX60DDU001025025 |
| AMEX60DD003254 | AMEX60DD003254 |
| AMEX60DDU001028825 | AMEX60DDU001028825 |
| AMEX60DDU001017275 | AMEX60DDU001017275 |
| AMEX60DDU001028713 | ROHU_019343[nr]\|ENV[hs] |
| AMEX60DD006186 | DR999_PMT03316[nr]\|HMGCL[hs] |
| AMEX60DDU001004396 | AMEX60DDU001004396 |

| | |
|---|---|
| AMEX60DD032157 | IL27RA |
| AMEX60DDU001016676 | LOC106705246[nr] |
| AMEX60DD037668 | OCRL |
| AMEX60DDU001021073 | AMEX60DDU001021073 |
| AMEX60DDU001036101 | AMEX60DDU001036101 |
| AMEX60DDU001017503 | AMEX60DDU001017503 |
| AMEX60DDU001004245 | AMEX60DDU001004245 |
| AMEX60DDU001013592 | AMEX60DDU001013592 |
| AMEX60DDU001001398 | AMEX60DDU001001398 |
| AMEX60DDU001018422 | RNF166[nr] |
| AMEX60DD022021 | ULK4[nr]\|DKFZP434E1822[hs] |
| AMEX60DDU001032950 | AMEX60DDU001032950 |
| AMEX60DDU001004250 | AMEX60DDU001004250 |
| AMEX60DD016268 | UY3_02149[nr] |
| AMEX60DD010809 | PFDN6 |
| AMEX60DD017384 | DR999_PMT18662[nr] |
| AMEX60DD043593 | MBOAT4 |
| AMEX60DDU001015950 | LOC115816455[nr] |
| AMEX60DDU001011018 | AMEX60DDU001011018 |
| AMEX60DDU001001341 | AMEX60DDU001001341 |
| AMEX60DD056351 | PTPRN |
| AMEX60DD007482 | LAMB1 |
| AMEX60DDU001038004 | MGC145244[nr] |
| AMEX60DD004929 | KCNA4 |
| AMEX60DD055699 | OLA1 |
| AMEX60DD010545 | LOC115081595[nr]\|TRIM41[hs] |
| AMEX60DD042902 | GRAMD2B |
| AMEX60DD045487 | DPX16_12726[nr] |
| AMEX60DDU001006438 | AMEX60DDU001006438 |
| AMEX60DDU001024508 | AMEX60DDU001024508 |
| AMEX60DDU001026443 | AMEX60DDU001026443 |
| AMEX60DD044402 | AMEX60DD044402 |
| AMEX60DDU001027172 | AMEX60DDU001027172 |
| AMEX60DDU001026046 | LOC106706345[nr]\|TMEM161B[hs] |
| AMEX60DD021581 | AMEX60DD021581 |
| AMEX60DD018547 | NUDT21[nr] |
| AMEX60DD022211 | LOC108785676[nr] |
| AMEX60DDU001016766 | AMEX60DDU001016766 |
| AMEX60DDU001009855 | PARPI_0008250[nr] |
| AMEX60DD042217 | PARPI_0029436[nr] |
| AMEX60DD007586 | AB205_0119900[nr]\|LUM[hs] |
| AMEX60DD038918 | C2H18ORF21[nr]\|C18ORF21[hs] |
| AMEX60DD051598 | AMEX60DD051598 |
| AMEX60DDU001004044 | AMEX60DDU001004044 |
| AMEX60DD014709 | AMEX60DD014709 |

| | |
| --- | --- |
| AMEX60DD043750 | PIGG |
| AMEX60DDU001011005 | AMEX60DDU001011005 |
| AMEX60DD014456 | LOC104168669[nr]\|AP3D1[hs] |
| AMEX60DDU001005556 | LOC115374818[nr] |
| AMEX60DD055307 | ZC3H15 |
| AMEX60DDU001005890 | AMEX60DDU001005890 |
| AMEX60DDU001037144 | AMEX60DDU001037144 |
| AMEX60DDU001004520 | LOC112842973[nr] |
| AMEX60DD036410 | AMEX60DD036410 |
| AMEX60DD010971 | GNL1 |
| AMEX60DD000485 | LOC105527942[nr]\|C12ORF43[hs] |
| AMEX60DD005333 | NDUFS3 |
| AMEX60DD029410 | AMEX60DD029410 |
| AMEX60DDU001004121 | AMEX60DDU001004121 |
| AMEX60DDU001010396 | DNAH10[nr] |
| AMEX60DDU001026252 | AMEX60DDU001026252 |
| AMEX60DDU001000279 | D9C73_028119[nr]\|RTL1[hs] |
| AMEX60DD031532 | LOC115080461[nr] |
| AMEX60DD009562 | IRF9[nr]\|IRF8[hs] |
| AMEX60DDU001010980 | AMEX60DDU001010980 |
| AMEX60DDU001033190 | AMEX60DDU001033190 |
| AMEX60DDU001007113 | AMEX60DDU001007113 |
| AMEX60DD011915 | RTF1 |
| AMEX60DDU001016983 | AMEX60DDU001016983 |
| AMEX60DDU001001164 | AMEX60DDU001001164 |
| AMEX60DDU001029930 | AMEX60DDU001029930 |
| AMEX60DDU001021310 | AMEX60DDU001021310 |
| AMEX60DD056432 | AMEX60DD056432 |
| AMEX60DD042088 | AMEX60DD042088 |
| AMEX60DDU001007769 | AMEX60DDU001007769 |
| AMEX60DDU001000242 | AMEX60DDU001000242 |
| AMEX60DDU001012305 | AMEX60DDU001012305 |
| AMEX60DDU001022916 | AMEX60DDU001022916 |
| AMEX60DDU001001258 | AMEX60DDU001001258 |
| AMEX60DDU001011149 | AMEX60DDU001011149 |
| AMEX60DDU001026948 | AMEX60DDU001026948 |
| AMEX60DD033039 | LOC112547415[nr]\|UBXN2A[hs] |
| AMEX60DD055749 | COBLL1 |
| AMEX60DD002193 | PARPI_0014716[nr]\|ACSL3[hs] |
| AMEX60DDU001014890 | AMEX60DDU001014890 |
| AMEX60DD011068 | SIVA1 |
| AMEX60DD032304 | ZNF84[hs] |
| AMEX60DD012809 | GNB2 |
| AMEX60DD006180 | PITHD1 |
| AMEX60DDU001006999 | AMEX60DDU001006999 |

| | |
| --- | --- |
| AMEX60DD033334 | AMEX60DD033334 |
| AMEX60DDU001007776 | LOC108785065[nr] |
| AMEX60DDU001018876 | GSONMT00045911001[nr] |
| AMEX60DD046805 | RSPH1[hs] |
| AMEX60DD052373 | NECAP2 |
| AMEX60DD023511 | LOC115091271[nr]\|CAND1[hs] |
| AMEX60DDU001027035 | AMEX60DDU001027035 |
| AMEX60DD026795 | C16H12ORF57[nr]\|C12ORF57[hs] |
| AMEX60DD054198 | C13H11ORF54[nr]\|C11ORF54[hs] |
| AMEX60DDU001035078 | AMEX60DDU001035078 |
| AMEX60DDU001026421 | AMEX60DDU001026421 |
| AMEX60DDU001009198 | VMD2[nr] |
| AMEX60DDU001041212 | AMEX60DDU001041212 |
| AMEX60DDU001016912 | LOC108703992[nr] |
| AMEX60DD019392 | DOCK7[nr]\|DOCK6[hs] |
| AMEX60DDU001031988 | AMEX60DDU001031988 |
| AMEX60DD011702 | LOC115477049[nr]\|HHIPL1[hs] |
| AMEX60DDU001016352 | LOC112543511[nr] |
| AMEX60DD056556 | AMEX60DD056556 |
| AMEX60DD052037 | SVBP |
| AMEX60DDU001021030 | AMEX60DDU001021030 |
| AMEX60DD036838 | AMEX60DD036838 |
| AMEX60DDU001002013 | NIT1 |
| AMEX60DD009937 | COL1A1 |
| AMEX60DD041909 | NADK2 |
| AMEX60DDU001010802 | AMEX60DDU001010802 |
| AMEX60DDU001007297 | AMEX60DDU001007297 |
| AMEX60DDU001000017 | AMEX60DDU001000017 |
| AMEX60DDU001008119 | LOC103278197[nr] |
| AMEX60DDU001037823 | AMEX60DDU001037823 |
| AMEX60DDU001026407 | AMEX60DDU001026407 |
| AMEX60DDU001010134 | LOC115381268[nr] |
| AMEX60DD043324 | NACA |
| AMEX60DD003542 | PCSK6 |
| AMEX60DDU001037547 | AMEX60DDU001037547 |
| AMEX60DD005349 | FNBP4 |
| AMEX60DD002023 | LOC115098791[nr]\|PROS1[hs] |
| AMEX60DD046600 | AMEX60DD046600 |
| AMEX60DDU001025822 | AMEX60DDU001025822 |
| AMEX60DD039770 | NSMAF |
| AMEX60DDU001017492 | AMEX60DDU001017492 |
| AMEX60DD005484 | AMEX60DD005484 |
| AMEX60DD050815 | AMEX60DD050815 |
| AMEX60DDU001009491 | AMEX60DDU001009491 |
| AMEX60DDU001040608 | AMEX60DDU001040608 |

| | |
|---|---|
| AMEX60DDU001008500 | LOC107385082[nr] |
| AMEX60DDU001004696 | LOC108800739[nr] |
| AMEX60DDU001029044 | NAG13[hs] |
| AMEX60DD053237 | PDZD8 |
| AMEX60DDU001000522 | LOC102428477[nr]\|USP7[hs] |
| AMEX60DD041231 | PRDM9[nr]\|ZNF615[hs] |
| AMEX60DDU001012336 | LOC115088534[nr]\|HARBI1[hs] |
| AMEX60DD029752 | R3HDM2 |
| AMEX60DD010098 | AB205_0156130[nr]\|KRT13[hs] |
| AMEX60DD016939 | WDR3[nr] |
| AMEX60DDU001000960 | LOC109111278[nr] |
| AMEX60DDU001006937 | AMEX60DDU001006937 |
| AMEX60DDU001030423 | AMEX60DDU001030423 |
| AMEX60DD016368 | AMEX60DD016368 |
| AMEX60DD035871 | AMEX60DD035871 |
| AMEX60DD052724 | AMEX60DD052724 |
| AMEX60DD046636 | UY3_06693[nr] |
| AMEX60DD024723 | FKRP |
| AMEX60DD021012 | ZFPL1 |
| AMEX60DDU001037872 | AMEX60DDU001037872 |
| AMEX60DD044904 | N/A |
| AMEX60DD018277 | TADA1 |
| AMEX60DD024157 | DCAF1 |
| AMEX60DDU001001529 | AMEX60DDU001001529 |
| AMEX60DDU001009618 | AMEX60DDU001009618 |
| AMEX60DDU001025621 | AMEX60DDU001025621 |
| AMEX60DD044536 | PLA2G12A |
| AMEX60DD043436 | JAK2 |
| AMEX60DD001596 | BRCC3 |
| AMEX60DDU001000256 | AMEX60DDU001000256 |
| AMEX60DD010167 | CALCOCO2 |
| AMEX60DDU001001902 | AMEX60DDU001001902 |
| AMEX60DD010355 | AMEX60DD010355 |
| AMEX60DDU001019156 | AMEX60DDU001019156 |
| AMEX60DDU001041560 | AMEX60DDU001041560 |
| AMEX60DDU001033994 | AMEX60DDU001033994 |
| AMEX60DDU001021988 | AMEX60DDU001021988 |
| AMEX60DD026719 | AMEX60DD026719 |
| AMEX60DDU001000506 | AMEX60DDU001000506 |
| AMEX60DD026282 | LOC115083836[nr]\|ZFP1[hs] |
| AMEX60DD029376 | MICALL1 |
| AMEX60DD040627 | AMEX60DD040627 |
| AMEX60DD000477 | PATZ1 |
| AMEX60DDU001001628 | LOC115079566[nr]\|ACSBG2[hs] |
| AMEX60DDU001010031 | LOC114150198[nr] |

| | |
|---|---|
| AMEX60DDU001016799 | AMEX60DDU001016799 |
| AMEX60DD050208 | AMEX60DD050208 |
| AMEX60DD041512 | STOML2 |
| AMEX60DD054240 | DNAJC30 |
| AMEX60DDU001009023 | AMEX60DDU001009023 |
| AMEX60DDU001032381 | AMEX60DDU001032381 |
| AMEX60DDU001005719 | AMEX60DDU001005719 |
| AMEX60DD013497 | DR999_PMT10889[nr]\|APC2[hs] |
| AMEX60DD029553 | AMEX60DD029553 |
| AMEX60DDU001023496 | AMEX60DDU001023496 |
| AMEX60DD052050 | LOC102460270[nr] |
| AMEX60DD049627 | CTSC |
| AMEX60DDU001002978 | AMEX60DDU001002978 |
| AMEX60DDU001016382 | AMEX60DDU001016382 |
| AMEX60DDU001040707 | AMEX60DDU001040707 |
| AMEX60DDU001027929 | AMEX60DDU001027929 |
| AMEX60DD011161 | TGFB3 |
| AMEX60DD009129 | AMEX60DD009129 |
| AMEX60DD023474 | AMEX60DD023474 |
| AMEX60DDU001040417 | LOC112543511[nr] |
| AMEX60DDU001001663 | AMEX60DDU001001663 |
| AMEX60DDU001038034 | AMEX60DDU001038034 |
| AMEX60DDU001036756 | LOC104545596[nr]\|DLG3[hs] |
| AMEX60DDU001035108 | LOC102461666[nr] |
| AMEX60DDU001038850 | AMEX60DDU001038850 |
| AMEX60DD010139 | LOC101342251[nr]\|IGFBP4[hs] |
| AMEX60DDU001023333 | LOC115093430[nr] |
| AMEX60DD035201 | FH |
| AMEX60DD055713 | NOSTRIN |
| AMEX60DD015439 | SMPD3 |
| AMEX60DDU001027798 | AMEX60DDU001027798 |
| AMEX60DD020176 | AMEX60DD020176 |
| AMEX60DD001638 | AMEX60DD001638 |
| AMEX60DDU001027611 | LOC115088534[nr]\|HARBI1[hs] |
| AMEX60DD026176 | LOC115356824[nr] |
| AMEX60DD052501 | AMEX60DD052501 |
| AMEX60DDU001001823 | AMEX60DDU001001823 |
| AMEX60DDU001039917 | AMEX60DDU001039917 |
| AMEX60DDU001040517 | AMEX60DDU001040517 |
| AMEX60DDU001027472 | ORF2P[nr] |
| AMEX60DDU001039346 | AMEX60DDU001039346 |
| AMEX60DD021010 | CNOT11 |
| AMEX60DD052668 | LOC115096210[nr]\|VENTX[hs] |
| AMEX60DD048520 | TLR7[hs] |
| AMEX60DDU001010522 | LOC116045588[nr] |

| | |
|---|---|
| AMEX60DDU001026440 | AMEX60DDU001026440 |
| AMEX60DDU001033201 | LOC102461666[nr] |
| AMEX60DD011951 | LOC113837993[nr] |
| AMEX60DD020571 | AMEX60DD020571 |
| AMEX60DD007857 | AMEX60DD007857 |
| AMEX60DDU001039530 | AMEX60DDU001039530 |
| AMEX60DDU001023161 | AMEX60DDU001023161 |
| AMEX60DDU001040078 | AMEX60DDU001040078 |
| AMEX60DD037306 | CD99L2 |
| AMEX60DDU001034918 | AMEX60DDU001034918 |
| AMEX60DDU001017041 | AMEX60DDU001017041 |
| AMEX60DDU001007954 | LOC116219103[nr] |
| AMEX60DD042907 | CADR_000004573[nr]\|MARCHF3[hs] |
| AMEX60DDU001028027 | AMEX60DDU001028027 |
| AMEX60DD000504 | TRIAP1 |
| AMEX60DD032920 | AMEX60DD032920 |
| AMEX60DD020396 | XELAEV_18047675MG[nr] |
| AMEX60DD044159 | XELAEV_18006514MG[nr] |
| AMEX60DDU001004500 | PPP3R1 |
| AMEX60DDU001017700 | AMEX60DDU001017700 |
| AMEX60DDU001021699 | ZNF618 |
| AMEX60DDU001041616 | AMEX60DDU001041616 |
| AMEX60DDU001010275 | PARPI_0027357[nr] |
| AMEX60DD055374 | UNC80 |
| AMEX60DDU001020184 | AMEX60DDU001020184 |
| AMEX60DDU001036434 | LOC115088534[nr] |
| AMEX60DDU001030910 | AMEX60DDU001030910 |
| AMEX60DD030365 | SPDL1.L[nr]\|SPDL1[hs] |
| AMEX60DDU001028094 | AMEX60DDU001028094 |
| AMEX60DD021612 | EN2 |
| AMEX60DDU001021676 | AMEX60DDU001021676 |
| AMEX60DDU001034942 | LOC115088534[nr]\|HARBI1[hs] |
| AMEX60DD043609 | LOC115094265[nr]\|ZNF551[hs] |
| AMEX60DD056741 | LOC112117865[nr]\|LARS2[hs] |
| AMEX60DDU001014088 | AMEX60DDU001014088 |
| AMEX60DDU001030865 | AMEX60DDU001030865 |
| AMEX60DDU001036335 | AMEX60DDU001036335 |
| AMEX60DDU001001190 | AMEX60DDU001001190 |
| AMEX60DD051984 | GLUD1 |
| AMEX60DDU001001788 | AMEX60DDU001001788 |
| AMEX60DDU001033656 | AMEX60DDU001033656 |
| AMEX60DDU001023802 | AMEX60DDU001023802 |
| AMEX60DD009715 | AMEX60DD009715 |
| AMEX60DD011871 | L3HYPDH |
| AMEX60DDU001012782 | AMEX60DDU001012782 |

| | |
|---|---|
| AMEX60DD032316 | LOC108801633[nr]\|ZNF25[hs] |
| AMEX60DDU001003957 | LOC115084588[nr] |
| AMEX60DD012172 | AMEX60DD012172 |
| AMEX60DDU001012155 | AMEX60DDU001012155 |
| AMEX60DD001065 | AMEX60DD001065 |
| AMEX60DDU001001785 | AMEX60DDU001001785 |
| AMEX60DD045027 | GW7_10605[nr]\|HNRNPDL[hs] |
| AMEX60DD018388 | ALG14 |
| AMEX60DDU001033446 | AMEX60DDU001033446 |
| AMEX60DDU001020273 | AMEX60DDU001020273 |
| AMEX60DDU001000637 | AMEX60DDU001000637 |
| AMEX60DDU001021923 | AMEX60DDU001021923 |
| AMEX60DDU001000467 | AMEX60DDU001000467 |
| AMEX60DD031197 | LOC108700973[nr]\|ABCA5[hs] |
| AMEX60DDU001005181 | AMEX60DDU001005181 |
| AMEX60DDU001029117 | AMEX60DDU001029117 |
| AMEX60DD031533 | LOC115472519[nr] |
| AMEX60DD005152 | AMEX60DD005152 |
| AMEX60DD008337 | AMEX60DD008337 |
| AMEX60DD030585 | AMEX60DD030585 |
| AMEX60DDU001026706 | LOC115088534[nr] |
| AMEX60DDU001014869 | AMEX60DDU001014869 |
| AMEX60DDU001015522 | AMEX60DDU001015522 |
| AMEX60DDU001005861 | AMEX60DDU001005861 |
| AMEX60DDU001033992 | AMEX60DDU001033992 |
| AMEX60DD025197 | DNA2 |
| AMEX60DDU001025509 | AMEX60DDU001025509 |
| AMEX60DDU001000865 | XELAEV_18031350MG[nr] |
| AMEX60DD014035 | CPAMD8 |
| AMEX60DDU001018277 | AMEX60DDU001018277 |
| AMEX60DD035010 | AMEX60DD035010 |
| AMEX60DDU001031730 | LOC568735[nr] |
| AMEX60DD055638 | LOC100077491[nr]\|KLHL23[hs] |
| AMEX60DD015825 | TIPRL |
| AMEX60DD053356 | LOC105357518[nr] |
| AMEX60DD048007 | AMEX60DD048007 |
| AMEX60DD023464 | LSM3 |
| AMEX60DDU001021721 | AMEX60DDU001021721 |
| AMEX60DDU001020135 | AMEX60DDU001020135 |
| AMEX60DDU001018613 | AMEX60DDU001018613 |
| AMEX60DDU001035012 | PRKAB2 |
| AMEX60DDU001019949 | AMEX60DDU001019949 |
| AMEX60DD047764 | NIPA1 |
| AMEX60DD040245 | BAALC.L[nr] |
| AMEX60DD023285 | LOC115091190[nr] |

| | |
|---|---|
| AMEX60DDU001009071 | LOC115088534[nr]\|HARBI1[hs] |
| AMEX60DDU001001085 | AMEX60DDU001001085 |
| AMEX60DD015885 | AMEX60DD015885 |
| AMEX60DD024285 | AMEX60DD024285 |
| AMEX60DDU001010036 | AMEX60DDU001010036 |
| AMEX60DD043344 | AMEX60DD043344 |
| AMEX60DDU001028528 | D9C73_028124[nr] |
| AMEX60DD027518 | AMEX60DD027518 |
| AMEX60DDU001042182 | LOC115478996[nr] |
| AMEX60DD024145 | FANCD2 |
| AMEX60DD001152 | AMEX60DD001152 |
| AMEX60DDU001012668 | AMEX60DDU001012668 |
| AMEX60DD025645 | SLC35A2 |
| AMEX60DDU001028786 | AMEX60DDU001028786 |
| AMEX60DDU001032190 | AMEX60DDU001032190 |
| AMEX60DDU001013647 | AMEX60DDU001013647 |
| AMEX60DDU001019117 | LOC112543511[nr] |
| AMEX60DDU001038329 | PARPI_0003725[nr] |
| AMEX60DD051012 | AMEX60DD051012 |
| AMEX60DD019532 | AMEX60DD019532 |
| AMEX60DDU001001005 | AMEX60DDU001001005 |
| AMEX60DDU001012109 | GSONMT00027580001[nr] |
| AMEX60DD004615 | SDHAF2 |
| AMEX60DDU001009788 | AMEX60DDU001009788 |
| AMEX60DDU001000572 | AMEX60DDU001000572 |
| AMEX60DDU001038619 | AMEX60DDU001038619 |
| AMEX60DDU001007505 | LOC115084588[nr] |
| AMEX60DDU001035381 | AMEX60DDU001035381 |
| AMEX60DD003662 | AMEX60DD003662 |
| AMEX60DDU001012374 | AMEX60DDU001012374 |
| AMEX60DDU001024097 | AMEX60DDU001024097 |
| AMEX60DDU001005653 | AMEX60DDU001005653 |
| AMEX60DDU001026480 | AMEX60DDU001026480 |
| AMEX60DDU001026164 | AMEX60DDU001026164 |
| AMEX60DD002177 | CUL3 |
| AMEX60DD010637 | LOC115085991[nr]\|BTN2A2[hs] |
| AMEX60DDU001011146 | ROHU_010238[nr] |
| AMEX60DDU001038364 | AMEX60DDU001038364 |
| AMEX60DD034226 | SASH1 |
| AMEX60DDU001013380 | DHX36.S[nr] |
| AMEX60DD044831 | AMEX60DD044831 |
| AMEX60DD003508 | IGF-IR[nr]\|IGF1R[hs] |
| AMEX60DD055342 | ADPRH[nr] |
| AMEX60DD024799 | CCDC61 |
| AMEX60DDU001012973 | AMEX60DDU001012973 |

| | |
|---|---|
| AMEX60DDU001013761 | AMEX60DDU001013761 |
| AMEX60DD025760 | SMURF1 |
| AMEX60DDU001010406 | AMEX60DDU001010406 |
| AMEX60DDU001014642 | PARPI_0007950[nr]\|NAG13[hs] |
| AMEX60DD051887 | CHST3 |
| AMEX60DDU001016961 | AMEX60DDU001016961 |
| AMEX60DDU001014991 | AMEX60DDU001014991 |
| AMEX60DDU001040229 | AMEX60DDU001040229 |
| AMEX60DDU001002341 | AMEX60DDU001002341 |
| AMEX60DD049399 | AMEX60DD049399 |
| AMEX60DDU001038357 | AMEX60DDU001038357 |
| AMEX60DD004352 | LRP5 |
| AMEX60DDU001029273 | AMEX60DDU001029273 |
| AMEX60DDU001022282 | AMEX60DDU001022282 |
| AMEX60DD000765 | AMEX60DD000765 |
| AMEX60DDU001001636 | AMEX60DDU001001636 |
| AMEX60DDU001030493 | LOC108698892[nr] |
| AMEX60DD034822 | LOC115080442[nr]\|ZFP37[hs] |
| AMEX60DDU001029458 | AMEX60DDU001029458 |
| AMEX60DDU001024941 | AMEX60DDU001024941 |
| AMEX60DDU001036138 | AMEX60DDU001036138 |
| AMEX60DDU001003211 | ERAP1 |
| AMEX60DD034820 | ZNF180 |
| AMEX60DD041154 | AMEX60DD041154 |
| AMEX60DDU001001662 | LOC108703992[nr] |
| AMEX60DDU001023830 | AMEX60DDU001023830 |
| AMEX60DDU001016589 | AMEX60DDU001016589 |
| AMEX60DD007605 | MORF4L1 |
| AMEX60DDU001020318 | AMEX60DDU001020318 |
| AMEX60DD017065 | SPATA2L |
| AMEX60DDU001019774 | LOC106733006[nr] |
| AMEX60DDU001035266 | AMEX60DDU001035266 |
| AMEX60DD020411 | JPT2 |
| AMEX60DD008260 | AMEX60DD008260 |
| AMEX60DDU001020937 | AMEX60DDU001020937 |
| AMEX60DD052460 | DR999_PMT04901[nr]\|ZNF365[hs] |
| AMEX60DDU001039244 | AMEX60DDU001039244 |
| AMEX60DDU001007873 | BBIP1[nr] |
| AMEX60DD013362 | LOC115078123[nr] |
| AMEX60DDU001034024 | AMEX60DDU001034024 |
| AMEX60DD024089 | PCBP4 |
| AMEX60DD034175 | AMEX60DD034175 |
| AMEX60DD019242 | SLC44A5[nr]\|SLC44A2[hs] |
| AMEX60DDU001038143 | AMEX60DDU001038143 |
| AMEX60DDU001020988 | AMEX60DDU001020988 |

| | |
| --- | --- |
| AMEX60DDU001010426 | AMEX60DDU001010426 |
| AMEX60DDU001014432 | AMEX60DDU001014432 |
| AMEX60DD056276 | AMEX60DD056276 |
| AMEX60DD022696 | AMEX60DD022696 |
| AMEX60DDU001015402 | AMEX60DDU001015402 |
| AMEX60DD027660 | AMEX60DD027660 |
| AMEX60DD038168 | AMEX60DD038168 |
| AMEX60DD052522 | LOC108788872[nr]\|LIPA[hs] |
| AMEX60DD053297 | DR999_PMT07106[nr]\|HTRA1[hs] |
| AMEX60DDU001022442 | VMD2[nr] |
| AMEX60DDU001002454 | TAF6[nr] |
| AMEX60DDU001024414 | AMEX60DDU001024414 |
| AMEX60DD009566 | PSME1 |
| AMEX60DD055046 | LOC116043362[nr] |
| AMEX60DD000914 | LOC113746826[nr]\|LOC105373926[hs] |
| AMEX60DD049430 | CUL5 |
| AMEX60DD028444 | LOC109099806[nr]\|HARBI1[hs] |
| AMEX60DD014251 | AMEX60DD014251 |
| AMEX60DDU001010141 | LOC108783928[nr] |
| AMEX60DDU001010539 | LOC113120717[nr] |
| AMEX60DD026976 | YTHDF1 |
| AMEX60DDU001021461 | AMEX60DDU001021461 |
| AMEX60DD028070 | AMEX60DD028070 |
| AMEX60DDU001036413 | LOC112846766[nr]\|ERV3-2[hs] |
| AMEX60DDU001039842 | AMEX60DDU001039842 |
| AMEX60DD053738 | AMEX60DD053738 |
| AMEX60DDU001022273 | AMEX60DDU001022273 |
| AMEX60DD036285 | LOC104376238[nr]\|RPS25P6[hs] |
| AMEX60DDU001017825 | LOC106702273[nr]\|ENV[hs] |
| AMEX60DDU001013813 | AMEX60DDU001013813 |
| AMEX60DDU001033665 | AMEX60DDU001033665 |
| AMEX60DDU001035621 | AMEX60DDU001035621 |
| AMEX60DD009098 | ATP2B4[nr] |
| AMEX60DDU001019361 | AMEX60DDU001019361 |
| AMEX60DDU001000202 | CPT1A[hs] |
| AMEX60DD054138 | AMEX60DD054138 |
| AMEX60DD052875 | AMEX60DD052875 |
| AMEX60DD027099 | RNF213 |
| AMEX60DD000895 | AMEX60DD000895 |
| AMEX60DD020041 | AMEX60DD020041 |
| AMEX60DD047897 | AMEX60DD047897 |
| AMEX60DD036455 | ZNF318 |
| AMEX60DD027663 | AMEX60DD027663 |
| AMEX60DDU001024839 | AMEX60DDU001024839 |
| AMEX60DD029008 | AMEX60DD029008 |

| | |
|---|---|
| AMEX60DDU001027412 | AMEX60DDU001027412 |
| AMEX60DDU001034716 | AMEX60DDU001034716 |
| AMEX60DDU001012007 | AMEX60DDU001012007 |
| AMEX60DDU001001824 | AMEX60DDU001001824 |
| AMEX60DDU001034456 | AMEX60DDU001034456 |
| AMEX60DDU001029784 | AMEX60DDU001029784 |
| AMEX60DD005619 | AMEX60DD005619 |
| AMEX60DD047451 | AMEX60DD047451 |
| AMEX60DD049925 | AMEX60DD049925 |
| AMEX60DDU001027266 | LOC112547415[nr] |
| AMEX60DDU001024926 | AMEX60DDU001024926 |
| AMEX60DDU001025899 | AMEX60DDU001025899 |
| AMEX60DDU001041889 | AMEX60DDU001041889 |
| AMEX60DDU001016292 | AMEX60DDU001016292 |
| AMEX60DDU001024232 | AMEX60DDU001024232 |
| AMEX60DDU001031483 | AMEX60DDU001031483 |
| AMEX60DD003710 | LEO1[nr] |
| AMEX60DDU001000251 | POLD1 |
| AMEX60DDU001004580 | SDR39U1 |
| AMEX60DD015610 | ZNF180[nr] |
| AMEX60DDU001038988 | AMEX60DDU001038988 |
| AMEX60DDU001022405 | AMEX60DDU001022405 |
| AMEX60DD011112 | ZNF839 |
| AMEX60DD047242 | RUNX1 |
| AMEX60DD036786 | SDHA |
| AMEX60DDU001013250 | AMEX60DDU001013250 |
| AMEX60DDU001021740 | AMEX60DDU001021740 |
| AMEX60DDU001039894 | AMEX60DDU001039894 |
| AMEX60DDU001021181 | LOC114430585[nr]\|ENV[hs] |
| AMEX60DDU001022047 | WDR3[nr] |
| AMEX60DDU001026380 | AMEX60DDU001026380 |
| AMEX60DDU001035643 | AMEX60DDU001035643 |
| AMEX60DD011377 | AMEX60DD011377 |
| AMEX60DDU001033404 | AMEX60DDU001033404 |
| AMEX60DD004522 | MRPL23 |
| AMEX60DD051581 | AMEX60DD051581 |
| AMEX60DD027273 | AMEX60DD027273 |
| AMEX60DD012860 | AMEX60DD012860 |
| AMEX60DD042291 | MRPS36 |
| AMEX60DD041267 | AMEX60DD041267 |
| AMEX60DD015791 | AMEX60DD015791 |
| AMEX60DD015366 | CDH5 |
| AMEX60DD028199 | LOC109641883[nr] |
| AMEX60DD025486 | MAGIX[nr]\|MAGI1[hs] |
| AMEX60DDU001035429 | AMEX60DDU001035429 |

| | |
|---|---|
| AMEX60DDU001008075 | AMEX60DDU001008075 |
| AMEX60DDU001009152 | LOC112544000[nr] |
| AMEX60DD012930 | AMEX60DD012930 |
| AMEX60DD014103 | AMEX60DD014103 |
| AMEX60DD019854 | AMEX60DD019854 |
| AMEX60DD026204 | TMUB1 |
| AMEX60DDU001018627 | D9C73_028124[nr] |
| AMEX60DDU001007653 | AMEX60DDU001007653 |
| AMEX60DD027489 | DNTTIP1 |
| AMEX60DD052294 | GSONMT00055939001[nr] |
| AMEX60DD039475 | ESCO1 |
| AMEX60DDU001033084 | UY3_18302[nr] |
| AMEX60DD056254 | LOC115093416[nr]\|TIGD6[hs] |
| AMEX60DD055857 | ARL5A |
| AMEX60DDU001030047 | GSONMT00045911001[nr] |
| AMEX60DD042196 | ELOVL7 |
| AMEX60DDU001022986 | AMEX60DDU001022986 |
| AMEX60DD046961 | SPICE1 |
| AMEX60DDU001035633 | LOC111922776[nr] |
| AMEX60DDU001020709 | LOC112842973[nr] |
| AMEX60DDU001015264 | AMEX60DDU001015264 |
| AMEX60DD032624 | ASXL2 |
| AMEX60DDU001002034 | AMEX60DDU001002034 |
| AMEX60DD032057 | TRMT1 |
| AMEX60DDU001031657 | AMEX60DDU001031657 |
| AMEX60DDU001020011 | AMEX60DDU001020011 |
| AMEX60DD025467 | CCDC22 |
| AMEX60DD043423 | LOC102461666[nr] |
| AMEX60DD024701 | LOC102461666[nr] |
| AMEX60DD051036 | AMEX60DD051036 |
| AMEX60DD045834 | FBXL5 |
| AMEX60DDU001012616 | LOC114595149[nr] |
| AMEX60DDU001005648 | AMEX60DDU001005648 |
| AMEX60DD022060 | AMEX60DD022060 |
| AMEX60DD032885 | AMEX60DD032885 |
| AMEX60DD023953 | TREX1[nr]\|TREX2[hs] |
| AMEX60DDU001026927 | AMEX60DDU001026927 |
| AMEX60DDU001018036 | AMEX60DDU001018036 |
| AMEX60DDU001020455 | AMEX60DDU001020455 |
| AMEX60DDU001001191 | AMEX60DDU001001191 |
| AMEX60DD056655 | ZNF436[nr]\|ZNF79[hs] |
| AMEX60DDU001004910 | AMEX60DDU001004910 |
| AMEX60DDU001035537 | AMEX60DDU001035537 |
| AMEX60DD040724 | LOC101942188[nr]\|FEN1[hs] |
| AMEX60DDU001009192 | AMEX60DDU001009192 |

| | |
| --- | --- |
| AMEX60DD045308 | AMEX60DD045308 |
| AMEX60DD004571 | LOC115079536[nr]\|IFITM5[hs] |
| AMEX60DDU001014663 | LOC106910967[nr] |
| AMEX60DD008511 | AMEX60DD008511 |
| AMEX60DDU001014742 | LOC107577641[nr]\|VPS8[hs] |
| AMEX60DDU001037990 | LOC106910967[nr] |
| AMEX60DDU001033095 | LOC115426258[nr]\|HARBI1[hs] |
| AMEX60DDU001023934 | DNAJC13[nr] |
| AMEX60DD043256 | AMEX60DD043256 |
| AMEX60DDU001039467 | LOC112545658[nr] |
| AMEX60DDU001032789 | AMEX60DDU001032789 |
| AMEX60DDU001009025 | LOC115572840[nr] |
| AMEX60DDU001006968 | AMEX60DDU001006968 |
| AMEX60DD045395 | AMEX60DD045395 |
| AMEX60DDU001031841 | LOC106930792[nr] |
| AMEX60DD016765 | GCSH |
| AMEX60DD044137 | LOC115459114[nr]\|CXCL8[hs] |
| AMEX60DD046541 | LOC103281413[nr]\|ZNF268[hs] |
| AMEX60DD006168 | LOC108701822[nr] |
| AMEX60DDU001033855 | AMEX60DDU001033855 |
| AMEX60DDU001026606 | AMEX60DDU001026606 |
| AMEX60DD054391 | GSONMT00038845001[nr]\|AP2B1[hs] |
| AMEX60DD027158 | RBCK1 |
| AMEX60DD037266 | AMEX60DD037266 |
| AMEX60DDU001010178 | AMEX60DDU001010178 |
| AMEX60DDU001007463 | AMEX60DDU001007463 |
| AMEX60DDU001007077 | AMEX60DDU001007077 |
| AMEX60DD055920 | LOC108698892[nr]\|ERV3-2[hs] |
| AMEX60DD000054 | LOC110222103[nr]\|UBC[hs] |
| AMEX60DDU001028614 | AMEX60DDU001028614 |
| AMEX60DDU001004756 | LOC112151066[nr] |
| AMEX60DD024101 | TEX264 |
| AMEX60DD017799 | HSF4[nr] |
| AMEX60DDU001009066 | AMEX60DDU001009066 |
| AMEX60DD003912 | PEAK1 |
| AMEX60DDU001018051 | LOC109069697[nr] |
| AMEX60DDU001039062 | XELAEV_18005991MG[nr] |
| AMEX60DDU001024706 | AMEX60DDU001024706 |
| AMEX60DDU001001546 | AMEX60DDU001001546 |
| AMEX60DDU001002024 | LOC115407143[nr] |
| AMEX60DD032733 | LOC115088184[nr] |
| AMEX60DD012069 | TTBK2 |
| AMEX60DD003647 | AMEX60DD003647 |
| AMEX60DDU001018004 | AMEX60DDU001018004 |
| AMEX60DDU001016712 | PARPI_0010532[nr] |

| | |
|---|---|
| AMEX60DD051601 | LOC102446543[nr]\|AGMAT[hs] |
| AMEX60DDU001005734 | IP6K3[nr] |
| AMEX60DDU001021912 | AMEX60DDU001021912 |
| AMEX60DD038510 | NUP153 |
| AMEX60DDU001033602 | LOC106737847[nr] |
| AMEX60DD034655 | ARG1[nr] |
| AMEX60DDU001024215 | AMEX60DDU001024215 |
| AMEX60DD035699 | LOC101936702[nr]\|GZF1[hs] |
| AMEX60DDU001027524 | AMEX60DDU001027524 |
| AMEX60DD042073 | AMEX60DD042073 |
| AMEX60DD023584 | SUMF1[nr] |
| AMEX60DD031990 | CNN1 |
| AMEX60DDU001023175 | AMEX60DDU001023175 |
| AMEX60DDU001020541 | AMEX60DDU001020541 |
| AMEX60DDU001006217 | D9C73_028345[nr] |
| AMEX60DDU001010609 | LRWD1 |
| AMEX60DD034093 | PREP |
| AMEX60DD036660 | LOC110070407[nr] |
| AMEX60DD049041 | ESD |
| AMEX60DDU001041245 | AMEX60DDU001041245 |
| AMEX60DD010651 | AMEX60DD010651 |
| AMEX60DD013904 | DDA1 |
| AMEX60DD047671 | SYTL5 |
| AMEX60DD044999 | LSM6 |
| AMEX60DDU001001876 | AMEX60DDU001001876 |
| AMEX60DD028376 | PARPI_0016395[nr]\|MAPK3[hs] |
| AMEX60DD042467 | RAD17 |
| AMEX60DDU001029746 | AMEX60DDU001029746 |
| AMEX60DDU001034406 | BBIP1[nr] |
| AMEX60DD011875 | DAAM1 |
| AMEX60DDU001014180 | AMEX60DDU001014180 |
| AMEX60DDU001017393 | AMEX60DDU001017393 |
| AMEX60DDU001010652 | AMEX60DDU001010652 |
| AMEX60DD036636 | LOC106702273[nr] |
| AMEX60DD022944 | CLIC2 |
| AMEX60DD049129 | LOC112117662[nr]\|NEK3[hs] |
| AMEX60DDU001016630 | AMEX60DDU001016630 |
| AMEX60DDU001003021 | AMEX60DDU001003021 |
| AMEX60DDU001035051 | LOC115088534[nr]\|HARBI1[hs] |
| AMEX60DDU001041390 | AMEX60DDU001041390 |
| AMEX60DD046000 | AMEX60DD046000 |
| AMEX60DD050344 | PTGES[nr] |
| AMEX60DD043084 | AK3[nr] |
| AMEX60DDU001034141 | AMEX60DDU001034141 |
| AMEX60DDU001018509 | AMEX60DDU001018509 |

| | |
| --- | --- |
| AMEX60DD029545 | PCBP2 |
| AMEX60DD041384 | LOC115079620[nr] |
| AMEX60DDU001014851 | AMEX60DDU001014851 |
| AMEX60DD036590 | LOC107300460[nr]\|ZNF397[hs] |
| AMEX60DD042258 | LOC106581431[nr]\|LOC107986982[hs] |
| AMEX60DD004117 | AMEX60DD004117 |
| AMEX60DD040107 | AMEX60DD040107 |
| AMEX60DD017779 | DDX28[nr] |
| AMEX60DDU001032817 | AMEX60DDU001032817 |
| AMEX60DDU001024535 | AMEX60DDU001024535 |
| AMEX60DD043388 | AMEX60DD043388 |
| AMEX60DD041143 | LOC105299539[nr]\|ZNF300[hs] |
| AMEX60DDU001040308 | AMEX60DDU001040308 |
| AMEX60DD036615 | PRDM9 |
| AMEX60DDU001002755 | LOC106706602[nr] |
| AMEX60DD019035 | LOC107511581[nr]\|CTBS[hs] |
| AMEX60DDU001028631 | AMEX60DDU001028631 |
| AMEX60DDU001028758 | AMEX60DDU001028758 |
| AMEX60DDU001004881 | UY3_10192[nr] |
| AMEX60DD031837 | AMEX60DD031837 |
| AMEX60DD000362 | SLC2A11 |
| AMEX60DD035579 | TNFAIP3 |
| AMEX60DD005338 | AMEX60DD005338 |
| AMEX60DDU001018035 | AMEX60DDU001018035 |
| AMEX60DD046179 | ASZ78_007054[nr]\|ADRA1D[hs] |
| AMEX60DDU001003923 | LOC102444972[nr] |
| AMEX60DD017899 | LYPA_23C011637[nr]\|RPS14[hs] |
| AMEX60DD034164 | NUS1 |
| AMEX60DDU001006904 | PARPI_0024411[nr] |
| AMEX60DD039840 | LOC115085416[nr]\|SGK3[hs] |
| AMEX60DDU001009616 | E1301_TTI005140[nr] |
| AMEX60DDU001035918 | AMEX60DDU001035918 |
| AMEX60DD054843 | NEK8 |
| AMEX60DD030980 | LOC108698892[nr]\|ERV3-2[hs] |
| AMEX60DDU001031446 | AMEX60DDU001031446 |
| AMEX60DD019376 | PGM1[nr] |
| AMEX60DD048126 | AMEX60DD048126 |
| AMEX60DD037305 | HMGB3.S[nr]\|HMGB3[hs] |
| AMEX60DDU001010218 | AMEX60DDU001010218 |
| AMEX60DDU001012344 | AMEX60DDU001012344 |
| AMEX60DDU001039155 | AMEX60DDU001039155 |
| AMEX60DDU001021021 | AMEX60DDU001021021 |
| AMEX60DDU001027542 | AMEX60DDU001027542 |
| AMEX60DDU001042084 | AMEX60DDU001042084 |
| AMEX60DD053107 | AMEX60DD053107 |

| | |
|---|---|
| AMEX60DDU001014501 | LOC116220005[nr] |
| AMEX60DDU001006932 | LOC101944505[nr] |
| AMEX60DDU001005871 | AMEX60DDU001005871 |
| AMEX60DD035020 | SLC16A10 |
| AMEX60DD011609 | AMEX60DD011609 |
| AMEX60DD012524 | AMEX60DD012524 |
| AMEX60DDU001000765 | LLAP_11457[nr] |
| AMEX60DDU001016879 | AMEX60DDU001016879 |
| AMEX60DD025390 | CSKMT |
| AMEX60DD022329 | Y1Q_0017852[nr] |
| AMEX60DDU001003443 | AMEX60DDU001003443 |
| AMEX60DDU001008963 | AMEX60DDU001008963 |
| AMEX60DDU001010908 | AMEX60DDU001010908 |
| AMEX60DD011579 | TOGARAM1 |
| AMEX60DDU001012835 | LOC101531646[nr]\|ZNF25[hs] |
| AMEX60DD006057 | CIB84_010863[nr]\|TMEM39B[hs] |
| AMEX60DD020857 | PRKRA[nr] |
| AMEX60DD053734 | LOC115074559[nr] |
| AMEX60DD001520 | EIF4G1 |
| AMEX60DD047972 | SCML2 |
| AMEX60DD008390 | LOC106049855[nr]\|ZNF268[hs] |
| AMEX60DD015142 | AMEX60DD015142 |
| AMEX60DD015668 | AMEX60DD015668 |
| AMEX60DD017774 | AMEX60DD017774 |
| AMEX60DD017984 | AMEX60DD017984 |
| AMEX60DD014152 | CRLF1 |
| AMEX60DDU001002031 | AMEX60DDU001002031 |
| AMEX60DDU001032599 | AMEX60DDU001032599 |
| AMEX60DDU001011421 | KLHL28 |
| AMEX60DD023946 | EIF4E3 |
| AMEX60DD035251 | RMDN2 |
| AMEX60DDU001038261 | LOC106732794[nr] |
| AMEX60DD005120 | AMEX60DD005120 |
| AMEX60DDU001035321 | AMEX60DDU001035321 |
| AMEX60DD023968 | AMEX60DD023968 |
| AMEX60DD029136 | LOC115643690[nr] |
| AMEX60DDU001012502 | AMEX60DDU001012502 |
| AMEX60DD030847 | TRIM65 |
| AMEX60DD010835 | AMEX60DD010835 |
| AMEX60DD037241 | UBE2A[nr] |
| AMEX60DD035649 | LOC115087033[nr] |
| AMEX60DD022973 | AMEX60DD022973 |
| AMEX60DD026064 | AMEX60DD026064 |
| AMEX60DDU001038001 | VMD2[nr] |
| AMEX60DD035865 | NRXN1 |

| | |
|---|---|
| AMEX60DDU001005309 | AMEX60DDU001005309 |
| AMEX60DDU001010443 | AMEX60DDU001010443 |
| AMEX60DDU001003519 | AMEX60DDU001003519 |
| AMEX60DDU001028808 | AMEX60DDU001028808 |
| AMEX60DDU001018127 | LOC115424892[nr] |
| AMEX60DDU001005732 | AMEX60DDU001005732 |
| AMEX60DDU001004757 | AMEX60DDU001004757 |
| AMEX60DD048550 | AMEX60DD048550 |
| AMEX60DDU001005974 | AMEX60DDU001005974 |
| AMEX60DDU001018150 | AMEX60DDU001018150 |
| AMEX60DD045925 | TBC1D14 |
| AMEX60DD053435 | LOC107106186[nr]\|PRDM9[hs] |
| AMEX60DDU001001051 | LOC115084588[nr] |
| AMEX60DD011051 | PPP1R13B |
| AMEX60DD002239 | LOC101880542[nr]\|SEPTIN2[hs] |
| AMEX60DDU001031050 | AMEX60DDU001031050 |
| AMEX60DDU001009968 | PARPI_0033362[nr] |
| AMEX60DD029776 | DNTS_015583[nr]\|PIP4K2B[hs] |
| AMEX60DD053100 | BBIP1[hs] |
| AMEX60DDU001025135 | PARPI_0017429[nr] |
| AMEX60DDU001041701 | LOC106513433[nr] |
| AMEX60DDU001014760 | AMEX60DDU001014760 |
| AMEX60DDU001034129 | LOC115572840[nr] |
| AMEX60DDU001037335 | AMEX60DDU001037335 |
| AMEX60DD019724 | CYP4B1[hs] |
| AMEX60DDU001025415 | LOC115403625[nr] |
| AMEX60DD046712 | N/A |
| AMEX60DDU001034396 | AMEX60DDU001034396 |
| AMEX60DD038919 | AMEX60DD038919 |
| AMEX60DD012471 | ZNF300 |
| AMEX60DDU001030836 | AMEX60DDU001030836 |
| AMEX60DDU001028390 | AMEX60DDU001028390 |
| AMEX60DD049816 | DR999_PMT13485[nr]\|XRRA1[hs] |
| AMEX60DD025196 | LOC115098222[nr] |
| AMEX60DD047086 | AB205_0023170[nr] |
| AMEX60DDU001033846 | AMEX60DDU001033846 |
| AMEX60DDU001036908 | AMEX60DDU001036908 |
| AMEX60DDU001036459 | D4764_12G0003780[nr] |
| AMEX60DDU001029913 | AMEX60DDU001029913 |
| AMEX60DD055587 | OSBPL6 |
| AMEX60DD041374 | E1301_TTI023775[nr] |
| AMEX60DD040141 | PLEKHF2 |
| AMEX60DD013151 | N/A |
| AMEX60DD023486 | MRPS25 |
| AMEX60DDU001033061 | UY3_18302[nr] |

| | |
| --- | --- |
| AMEX60DDU001011104 | AMEX60DDU001011104 |
| AMEX60DD014105 | AMEX60DD014105 |
| AMEX60DD038421 | RANBP9 |
| AMEX60DDU001015729 | AMEX60DDU001015729 |
| AMEX60DD031588 | PBX1[hs] |
| AMEX60DD048584 | WWC3 |
| AMEX60DDU001021258 | AMEX60DDU001021258 |
| AMEX60DDU001031048 | D4764_04G0009950[nr] |
| AMEX60DD052248 | LOC108786592[nr]\|HGSNAT[hs] |
| AMEX60DDU001004197 | AMEX60DDU001004197 |
| AMEX60DD046029 | LOC102461666[nr] |
| AMEX60DD004403 | AMEX60DD004403 |
| AMEX60DD043774 | NDUFAF2 |
| AMEX60DDU001004212 | LOC115082671[nr] |
| AMEX60DDU001038844 | AMEX60DDU001038844 |
| AMEX60DD008682 | TSPAN2 |
| AMEX60DD035157 | DR999_PMT02207[nr]\|CALHM6[hs] |
| AMEX60DDU001037980 | AMEX60DDU001037980 |
| AMEX60DD007945 | LOC104041523[nr]\|PPP6R2[hs] |
| AMEX60DD049710 | RSF1 |
| AMEX60DDU001001539 | LOC112545447[nr] |
| AMEX60DDU001033332 | LOC109111278[nr] |
| AMEX60DDU001025305 | AMEX60DDU001025305 |
| AMEX60DD036350 | LOC115467387[nr]\|KCNK16[hs] |
| AMEX60DD028601 | AMEX60DD028601 |
| AMEX60DDU001006184 | LOC114441791[nr] |
| AMEX60DD055880 | KIF5C |
| AMEX60DDU001002673 | AMEX60DDU001002673 |
| AMEX60DDU001006848 | AMEX60DDU001006848 |
| AMEX60DDU001017268 | LOC115084588[nr] |
| AMEX60DDU001019478 | AMEX60DDU001019478 |
| AMEX60DD044160 | M91_14132[nr] |
| AMEX60DD019181 | GPSM2 |
| AMEX60DD055759 | FIGN |
| AMEX60DD017419 | LOC115081182[nr]\|FUT2[hs] |
| AMEX60DD045380 | IRF2 |
| AMEX60DD055503 | DR999_PMT18554[nr]\|USP40[hs] |
| AMEX60DD049930 | AMEX60DD049930 |
| AMEX60DD002179 | FAM124B |
| AMEX60DD024367 | AMEX60DD024367 |
| AMEX60DDU001009926 | AMEX60DDU001009926 |
| AMEX60DD050824 | ROHU_030003[nr]\|NYNRIN[hs] |
| AMEX60DD040544 | PHF20L1 |
| AMEX60DDU001020008 | AMEX60DDU001020008 |
| AMEX60DDU001019245 | AMEX60DDU001019245 |

| | |
| --- | --- |
| AMEX60DD002616 | EFHD1 |
| AMEX60DD034589 | LOC115088023[nr]\|ZSCAN30[hs] |
| AMEX60DD028480 | AMEX60DD028480 |
| AMEX60DDU001020017 | LOC108797154[nr] |
| AMEX60DD042553 | LOC113052382[nr]\|NYNRIN[hs] |
| AMEX60DDU001027608 | LOC115084588[nr] |
| AMEX60DDU001031562 | LOC112545447[nr] |
| AMEX60DDU001024655 | AMEX60DDU001024655 |
| AMEX60DD008389 | AMEX60DD008389 |
| AMEX60DD007181 | AMEX60DD007181 |
| AMEX60DD001346 | DDX56 |
| AMEX60DD027555 | B4GALT5 |
| AMEX60DDU001006557 | LOC109070705[nr] |
| AMEX60DDU001009073 | AMEX60DDU001009073 |
| AMEX60DD037088 | COX7B.L[nr]\|COX7B[hs] |
| AMEX60DD038479 | MBOAT1 |
| AMEX60DD048656 | LOC114033251[nr]\|DOCK9[hs] |
| AMEX60DD048659 | LOC114033251[nr]\|DOCK9[hs] |
| AMEX60DDU001006746 | AMEX60DDU001006746 |
| AMEX60DDU001041261 | LOC107983321[nr] |
| AMEX60DDU001007159 | AMEX60DDU001007159 |
| AMEX60DDU001018604 | AMEX60DDU001018604 |
| AMEX60DDU001034521 | LOC111568097[nr] |
| AMEX60DDU001032711 | AMEX60DDU001032711 |
| AMEX60DDU001031598 | LOC112547415[nr] |
| AMEX60DD048837 | LOC112238861[nr]\|CWF19L1[hs] |
| AMEX60DDU001035528 | AMEX60DDU001035528 |
| AMEX60DDU001032613 | LOC115424892[nr] |
| AMEX60DD040550 | AMEX60DD040550 |
| AMEX60DD034386 | PEX3 |
| AMEX60DDU001000630 | AMEX60DDU001000630 |
| AMEX60DD046193 | AMEX60DD046193 |
| AMEX60DDU001023592 | AMEX60DDU001023592 |
| AMEX60DDU001004958 | AMEX60DDU001004958 |
| AMEX60DDU001030057 | AMEX60DDU001030057 |
| AMEX60DDU001028144 | ROHU_019343[nr] |
| AMEX60DDU001042242 | D9C73_028124[nr] |
| AMEX60DD021764 | AMEX60DD021764 |
| AMEX60DD021770 | AMEX60DD021770 |
| AMEX60DDU001015012 | AMEX60DDU001015012 |
| AMEX60DDU001009141 | AMEX60DDU001009141 |
| AMEX60DDU001029348 | AMEX60DDU001029348 |
| AMEX60DDU001027413 | AMEX60DDU001027413 |
| AMEX60DDU001008000 | AMEX60DDU001008000 |
| AMEX60DDU001022014 | AMEX60DDU001022014 |

| | |
| --- | --- |
| AMEX60DDU001026220 | AMEX60DDU001026220 |
| AMEX60DDU001037835 | LOC105357518[nr]\|LOC105373926[hs] |
| AMEX60DDU001026233 | LOC106733090[nr] |
| AMEX60DDU001006160 | XELAEV_18000510MG[nr] |
| AMEX60DD032208 | LOC103346549[nr]\|ZNF544[hs] |
| AMEX60DD012277 | LOC108803380[nr]\|ZNF415[hs] |
| AMEX60DDU001019412 | AMEX60DDU001019412 |
| AMEX60DD028711 | CDK5RAP1 |
| AMEX60DDU001008809 | GASK1A |
| AMEX60DDU001039715 | AMEX60DDU001039715 |
| AMEX60DDU001036593 | LOC112543511[nr] |
| AMEX60DDU001018108 | AMEX60DDU001018108 |
| AMEX60DDU001024515 | AMEX60DDU001024515 |
| AMEX60DD018913 | AMEX60DD018913 |
| AMEX60DD021542 | AMEX60DD021542 |
| AMEX60DD033372 | AMEX60DD033372 |
| AMEX60DD043356 | AMEX60DD043356 |
| AMEX60DDU001026688 | LOC106098505[nr] |
| AMEX60DD053422 | LOC103041108[nr]\|ZNF729[hs] |
| AMEX60DDU001016998 | AMEX60DDU001016998 |
| AMEX60DD020579 | CEP20 |
| AMEX60DD010443 | AMEX60DD010443 |
| AMEX60DD003212 | FGF12 |
| AMEX60DDU001008865 | AMEX60DDU001008865 |
| AMEX60DDU001034257 | AMEX60DDU001034257 |
| AMEX60DDU001014216 | PEG10[nr]\|RTL1[hs] |
| AMEX60DDU001021956 | DPX16_23792[nr]\|ENV[hs] |
| AMEX60DD020438 | AMEX60DD020438 |
| AMEX60DD052425 | AMEX60DD052425 |
| AMEX60DDU001009154 | SEC24C |
| AMEX60DD014311 | SIL1 |
| AMEX60DD052290 | LOC108933690[nr]\|NSG1[hs] |
| AMEX60DD048816 | CLN5 |
| AMEX60DD015957 | ETV2[nr]\|FLI1[hs] |
| AMEX60DDU001013749 | AMEX60DDU001013749 |
| AMEX60DD008074 | AMEX60DD008074 |
| AMEX60DD038083 | STARD3NL |
| AMEX60DDU001030579 | AMEX60DDU001030579 |
| AMEX60DD049711 | RSF1[nr] |
| AMEX60DD039219 | ZADH2.L[nr]\|ZADH2[hs] |
| AMEX60DD026224 | SEPTIN12[nr]\|SEPTIN9[hs] |
| AMEX60DDU001001365 | D9C73_028124[nr] |
| AMEX60DDU001010326 | LOC112543511[nr] |
| AMEX60DDU001009547 | CCDC57[nr] |
| AMEX60DDU001005454 | AMEX60DDU001005454 |

| | |
| --- | --- |
| AMEX60DDU001037890 | AMEX60DDU001037890 |
| AMEX60DD025658 | AMEX60DD025658 |
| AMEX60DDU001019316 | AMEX60DDU001019316 |
| AMEX60DD015815 | AMEX60DD015815 |
| AMEX60DD052156 | AMEX60DD052156 |
| AMEX60DDU001033235 | AMEX60DDU001033235 |
| AMEX60DD042677 | D1ERTD622E[nr]\|MACIR[hs] |
| AMEX60DDU001014310 | AMEX60DDU001014310 |
| AMEX60DDU001032170 | LOC102281374[nr]\|ZFP2[hs] |
| AMEX60DD008846 | DENND2C |
| AMEX60DD048255 | AMEX60DD048255 |
| AMEX60DD002278 | PARPI_0000414[nr]\|MINDY4B[hs] |
| AMEX60DD037244 | LOC115481199[nr] |
| AMEX60DD014738 | AMEX60DD014738 |
| AMEX60DD018009 | AMEX60DD018009 |
| AMEX60DD020890 | AMEX60DD020890 |
| AMEX60DDU001005173 | AMEX60DDU001005173 |
| AMEX60DD045368 | EOD39_2771[nr]\|CDKN2AIP[hs] |
| AMEX60DDU001028955 | AMEX60DDU001028955 |
| AMEX60DDU001017351 | AMEX60DDU001017351 |
| AMEX60DD014343 | CACTIN |
| AMEX60DD044301 | ELOVL6 |
| AMEX60DD020022 | AMEX60DD020022 |
| AMEX60DD053764 | AMEX60DD053764 |
| AMEX60DD051582 | LOC115456670[nr]\|HES5[hs] |
| AMEX60DDU001041764 | AMEX60DDU001041764 |
| AMEX60DD050639 | LOC105578999[nr] |
| AMEX60DD023249 | LOC115094268[nr]\|ZNF10[hs] |
| AMEX60DDU001006730 | AMEX60DDU001006730 |
| AMEX60DDU001004542 | C1D |
| AMEX60DDU001016132 | AMEX60DDU001016132 |
| AMEX60DDU001005672 | AMEX60DDU001005672 |
| AMEX60DDU001027155 | AMEX60DDU001027155 |
| AMEX60DDU001018097 | AMEX60DDU001018097 |
| AMEX60DDU001001713 | AMEX60DDU001001713 |
| AMEX60DD013899 | AMEX60DD013899 |
| AMEX60DD002293 | AMEX60DD002293 |
| AMEX60DD004999 | AMEX60DD004999 |
| AMEX60DD043132 | AMEX60DD043132 |
| AMEX60DDU001028259 | AMEX60DDU001028259 |
| AMEX60DDU001033109 | LOC115084588[nr] |
| AMEX60DDU001037900 | LOC104941300[nr] |
| AMEX60DDU001013338 | AMEX60DDU001013338 |
| AMEX60DDU001035421 | AMEX60DDU001035421 |
| AMEX60DDU001006867 | AMEX60DDU001006867 |

| | |
| --- | --- |
| AMEX60DD046117 | RMND5A |
| AMEX60DD037230 | AMEX60DD037230 |
| AMEX60DDU001010113 | AMEX60DDU001010113 |
| AMEX60DD009264 | EMC4 |
| AMEX60DDU001004166 | AMEX60DDU001004166 |
| AMEX60DD043169 | GDA |
| AMEX60DDU001033445 | AMEX60DDU001033445 |
| AMEX60DD038252 | AMEX60DD038252 |
| AMEX60DD017882 | LOC115475856[nr]\|CMKLR1[hs] |
| AMEX60DD032588 | PREB |
| AMEX60DD019036 | CTBS |
| AMEX60DDU001010800 | PHYPO_G00144010[nr] |
| AMEX60DDU001039167 | AMEX60DDU001039167 |
| AMEX60DDU001015806 | AMEX60DDU001015806 |
| AMEX60DDU001015215 | AMEX60DDU001015215 |
| AMEX60DDU001034925 | E1301_TTI013099[nr] |
| AMEX60DD050757 | RABGAP1 |
| AMEX60DDU001041392 | AMEX60DDU001041392 |
| AMEX60DDU001003539 | AMEX60DDU001003539 |
| AMEX60DD031894 | RAVER1 |
| AMEX60DD001901 | AADAC |
| AMEX60DDU001012919 | AMEX60DDU001012919 |
| AMEX60DDU001018775 | AMEX60DDU001018775 |
| AMEX60DD021676 | AMEX60DD021676 |
| AMEX60DD025637 | EOD39_13027[nr]\|GDI1[hs] |
| AMEX60DD052431 | ARHGAP22 |
| AMEX60DD025681 | MMD2 |
| AMEX60DDU001036122 | AMEX60DDU001036122 |
| AMEX60DDU001040152 | AMEX60DDU001040152 |
| AMEX60DD049702 | ALG8 |
| AMEX60DDU001001798 | AMEX60DDU001001798 |
| AMEX60DDU001032394 | AMEX60DDU001032394 |
| AMEX60DDU001028562 | AMEX60DDU001028562 |
| AMEX60DDU001020399 | AMEX60DDU001020399 |
| AMEX60DD017250 | GINS2.L[nr] |
| AMEX60DD049786 | MRPL48 |
| AMEX60DD032771 | AMEX60DD032771 |
| AMEX60DD012066 | DR999_PMT19538[nr]\|CHURC1[hs] |
| AMEX60DDU001040188 | AMEX60DDU001040188 |
| AMEX60DD055193 | AMEX60DD055193 |
| AMEX60DD017331 | AMEX60DD017331 |
| AMEX60DDU001000330 | MRPL51[hs] |
| AMEX60DDU001020433 | AMEX60DDU001020433 |
| AMEX60DDU001016209 | LOC114595149[nr] |
| AMEX60DD016516 | MPV17L |

| | |
|---|---|
| AMEX60DD022088 | NUP42 |
| AMEX60DDU001001261 | SERPINH1 |
| AMEX60DDU001020873 | AMEX60DDU001020873 |
| AMEX60DD021552 | AMEX60DD021552 |
| AMEX60DDU001014350 | LOC107385082[nr]\|NYNRIN[hs] |
| AMEX60DDU001009372 | AMEX60DDU001009372 |
| AMEX60DD054334 | AMEX60DD054334 |
| AMEX60DDU001013075 | AMEX60DDU001013075 |
| AMEX60DDU001032244 | AMEX60DDU001032244 |
| AMEX60DDU001038344 | LOC115361035[nr] |
| AMEX60DDU001013947 | AMEX60DDU001013947 |
| AMEX60DD022656 | LRRC3B |
| AMEX60DD028474 | DUI87_05469[nr] |
| AMEX60DD013227 | AMEX60DD013227 |
| AMEX60DD049292 | LNX2 |
| AMEX60DDU001006453 | AMEX60DDU001006453 |
| AMEX60DDU001023173 | AMEX60DDU001023173 |
| AMEX60DD022665 | LOC116043362[nr] |
| AMEX60DDU001031239 | AMEX60DDU001031239 |
| AMEX60DD051847 | LOC107115643[nr]\|ZSWIM8[hs] |
| AMEX60DD026672 | AMEX60DD026672 |
| AMEX60DD037497 | HS6ST2 |
| AMEX60DD021296 | AMEX60DD021296 |
| AMEX60DDU001021322 | LOC102364091[nr] |
| AMEX60DD001640 | SOX2 |
| AMEX60DDU001019821 | AMEX60DDU001019821 |
| AMEX60DD035218 | ROHU_019343[nr] |
| AMEX60DDU001007328 | AMEX60DDU001007328 |
| AMEX60DDU001004617 | LOC115460730[nr] |
| AMEX60DD012651 | PLD2 |
| AMEX60DD021903 | AMEX60DD021903 |
| AMEX60DD038445 | NRSN1[nr] |
| AMEX60DDU001041716 | AMEX60DDU001041716 |
| AMEX60DDU001039616 | AMEX60DDU001039616 |
| AMEX60DDU001041794 | LOC106098505[nr] |
| AMEX60DDU001032800 | AMEX60DDU001032800 |
| AMEX60DD020271 | UBALD1 |
| AMEX60DDU001031460 | AMEX60DDU001031460 |
| AMEX60DD042122 | PLPP1 |
| AMEX60DDU001023780 | AMEX60DDU001023780 |
| AMEX60DDU001030150 | AMEX60DDU001030150 |
| AMEX60DD009836 | LOC115074046[nr]\|MYLK[hs] |
| AMEX60DDU001014767 | AMEX60DDU001014767 |
| AMEX60DDU001029967 | PARPI_0030662[nr] |
| AMEX60DDU001012351 | LOC114552212[nr] |

| | |
| --- | --- |
| AMEX60DD028817 | ARHGAP26[nr] |
| AMEX60DDU001039872 | LOC112545447[nr] |
| AMEX60DDU001010300 | AMEX60DDU001010300 |
| AMEX60DDU001041393 | AMEX60DDU001041393 |
| AMEX60DDU001016095 | LOC111922776[nr] |
| AMEX60DDU001011748 | AMEX60DDU001011748 |
| AMEX60DD047884 | ARHGEF7 |
| AMEX60DD006332 | LSM8.S[nr]\|LSM8[hs] |
| AMEX60DD001641 | LOC113406115[nr] |
| AMEX60DDU001030362 | L1TD1-LIKE[nr] |
| AMEX60DDU001023506 | LOC102461666[nr] |
| AMEX60DD051687 | P4HA1 |
| AMEX60DDU001017427 | AMEX60DDU001017427 |
| AMEX60DD019756 | MKNK1 |
| AMEX60DDU001022222 | AMEX60DDU001022222 |
| AMEX60DD044609 | AMEX60DD044609 |
| AMEX60DDU001015990 | AMEX60DDU001015990 |
| AMEX60DDU001038737 | AMEX60DDU001038737 |
| AMEX60DDU001026786 | AMEX60DDU001026786 |
| AMEX60DD056290 | WNT6.S[nr] |
| AMEX60DD018595 | NMNAT2 |
| AMEX60DDU001013674 | AMEX60DDU001013674 |
| AMEX60DDU001015728 | N/A |
| AMEX60DDU001006959 | AMEX60DDU001006959 |
| AMEX60DD022529 | HDAC8[nr] |
| AMEX60DDU001036376 | AMEX60DDU001036376 |
| AMEX60DDU001011830 | LOC114021760[nr]\|LOC105373926[hs] |
| AMEX60DD051584 | LOC108783990[nr]\|HES5[hs] |
| AMEX60DD018389 | TLCD4 |
| AMEX60DD036846 | LOC115575973[nr]\|LINC00504[hs] |
| AMEX60DDU001001340 | AMEX60DDU001001340 |
| AMEX60DDU001010848 | LOC102461666[nr] |
| AMEX60DDU001001400 | ZC3H18 |
| AMEX60DDU001019961 | AMEX60DDU001019961 |
| AMEX60DDU001039403 | LOC115481199[nr] |
| AMEX60DDU001004325 | AMEX60DDU001004325 |
| AMEX60DD044861 | SPATA5 |
| AMEX60DDU001007175 | AMEX60DDU001007175 |
| AMEX60DD045531 | AMEX60DD045531 |
| AMEX60DD026198 | LOC115461903[nr] |
| AMEX60DDU001031486 | AMEX60DDU001031486 |
| AMEX60DDU001029605 | AMEX60DDU001029605 |
| AMEX60DD019602 | AMEX60DD019602 |
| AMEX60DD024191 | AMEX60DD024191 |
| AMEX60DDU001014004 | AMEX60DDU001014004 |

| | |
| --- | --- |
| AMEX60DDU001016181 | LOC106705729[nr] |
| AMEX60DD010568 | AMEX60DD010568 |
| AMEX60DDU001003409 | AMEX60DDU001003409 |
| AMEX60DD015352 | AMEX60DD015352 |
| AMEX60DD022413 | AMEX60DD022413 |
| AMEX60DD029490 | AMEX60DD029490 |
| AMEX60DD037365 | AMEX60DD037365 |
| AMEX60DD022124 | STEAP1 |
| AMEX60DD040564 | ZFAT |
| AMEX60DDU001029828 | AMEX60DDU001029828 |
| AMEX60DDU001039679 | LOC112547415[nr] |
| AMEX60DD024572 | DPF1 |
| AMEX60DDU001027750 | AMEX60DDU001027750 |
| AMEX60DDU001040735 | AMEX60DDU001040735 |
| AMEX60DD020422 | EME2 |
| AMEX60DD054131 | GGNBP2 |
| AMEX60DD010029 | LOC115074010[nr]\|STK17A[hs] |
| AMEX60DDU001031241 | PARPI_0027357[nr] |
| AMEX60DDU001003991 | AMEX60DDU001003991 |
| AMEX60DDU001004557 | AMEX60DDU001004557 |
| AMEX60DDU001000523 | AMEX60DDU001000523 |
| AMEX60DDU001032624 | LOC115108710[nr] |
| AMEX60DDU001027548 | AMEX60DDU001027548 |
| AMEX60DD038086 | VPS41 |
| AMEX60DDU001037992 | AMEX60DDU001037992 |
| AMEX60DDU001013701 | AMEX60DDU001013701 |
| AMEX60DD054099 | VEZF1 |
| AMEX60DDU001014385 | AMEX60DDU001014385 |
| AMEX60DDU001040522 | AMEX60DDU001040522 |
| AMEX60DDU001013869 | E1301_TTI003913[nr]\|LOC340211[hs] |
| AMEX60DDU001024617 | LOC108784099[nr] |
| AMEX60DDU001013210 | LOC108700529[nr] |
| AMEX60DDU001019477 | AMEX60DDU001019477 |
| AMEX60DD018883 | RTL1 |
| AMEX60DD027643 | KCNK15[nr]\|KCNK9[hs] |
| AMEX60DDU001030569 | AMEX60DDU001030569 |
| AMEX60DDU001039597 | AMEX60DDU001039597 |
| AMEX60DD053726 | SDHD.L[nr]\|UNQ5809[hs] |
| AMEX60DD009889 | SLC25A39 |
| AMEX60DDU001028917 | AMEX60DDU001028917 |
| AMEX60DD031534 | LOC110594393[nr]\|ZNF135[hs] |
| AMEX60DD040661 | LOC108708171[nr]\|LYPD2[hs] |
| AMEX60DD001255 | PURB |
| AMEX60DD017592 | TRIM28[nr] |
| AMEX60DDU001039664 | AMEX60DDU001039664 |

| | |
| --- | --- |
| AMEX60DDU001015387 | AMEX60DDU001015387 |
| AMEX60DD045754 | SEPSECS |
| AMEX60DDU001029333 | AMEX60DDU001029333 |
| AMEX60DDU001023340 | AMEX60DDU001023340 |
| AMEX60DD012521 | LOC107576129[nr]\|LOC107986982[hs] |
| AMEX60DDU001014729 | AMEX60DDU001014729 |
| AMEX60DD016293 | LOC115466612[nr]\|NR1H2[hs] |
| AMEX60DDU001041510 | AMEX60DDU001041510 |
| AMEX60DDU001006518 | AMEX60DDU001006518 |
| AMEX60DD015454 | D9C73_028124[nr] |
| AMEX60DD013536 | AMEX60DD013536 |
| AMEX60DD044083 | SNCA |
| AMEX60DDU001004577 | LOC102351810[nr] |
| AMEX60DDU001021441 | AMEX60DDU001021441 |
| AMEX60DDU001021249 | AMEX60DDU001021249 |
| AMEX60DDU001019028 | XELAEV_18007375MG[nr]\|LOC440258[hs] |
| AMEX60DDU001028805 | LOC115090287[nr] |
| AMEX60DDU001024817 | AMEX60DDU001024817 |
| AMEX60DD048134 | LOC115091573[nr] |
| AMEX60DDU001032430 | AMEX60DDU001032430 |
| AMEX60DD053832 | AMEX60DD053832 |
| AMEX60DDU001016353 | AMEX60DDU001016353 |
| AMEX60DDU001034414 | AMEX60DDU001034414 |
| AMEX60DD048670 | LOC100914817[nr] |
| AMEX60DD012581 | SPEN[nr] |
| AMEX60DD046550 | LOC107983708[nr]\|ZNF84[hs] |
| AMEX60DD054156 | GSONMT00027580001[nr] |
| AMEX60DD018633 | ZNF184 |
| AMEX60DD003368 | AMEX60DD003368 |
| AMEX60DD035533 | AMEX60DD035533 |
| AMEX60DDU001002813 | AMEX60DDU001002813 |
| AMEX60DDU001019308 | LOC115465176[nr] |
| AMEX60DDU001025260 | LOC115561610[nr] |
| AMEX60DD034364 | EOD39_4356[nr]\|ARMC1[hs] |
| AMEX60DD041911 | AMEX60DD041911 |
| AMEX60DD008826 | LOC115426258[nr] |
| AMEX60DD011650 | FRMD6 |
| AMEX60DD046031 | AMEX60DD046031 |
| AMEX60DD003693 | FAM214A |
| AMEX60DD011454 | AREL1 |
| AMEX60DD011455 | AREL1 |
| AMEX60DDU001005842 | AMEX60DDU001005842 |
| AMEX60DDU001016051 | LOC108698892[nr] |
| AMEX60DDU001003575 | AMEX60DDU001003575 |
| AMEX60DDU001031860 | AMEX60DDU001031860 |

| | |
|---|---|
| AMEX60DD007301 | AMEX60DD007301 |
| AMEX60DDU001036688 | AMEX60DDU001036688 |
| AMEX60DD042028 | FGF10 |
| AMEX60DD013903 | MRPL34 |
| AMEX60DD026781 | LOC102346521[nr]\|SLC25A36[hs] |
| AMEX60DDU001020715 | LOC115088534[nr]\|HARBI1[hs] |
| AMEX60DD026134 | LOC112547415[nr] |
| AMEX60DD038120 | AMEX60DD038120 |
| AMEX60DDU001028740 | LOC108696311[nr] |
| AMEX60DDU001004348 | AMEX60DDU001004348 |
| AMEX60DDU001009759 | AMEX60DDU001009759 |
| AMEX60DDU001027477 | AMEX60DDU001027477 |
| AMEX60DD001649 | DCUN1D1 |
| AMEX60DDU001000395 | AMEX60DDU001000395 |
| AMEX60DD004312 | AMEX60DD004312 |
| AMEX60DD010806 | RGL2 |
| AMEX60DDU001024504 | AMEX60DDU001024504 |
| AMEX60DDU001028041 | AMEX60DDU001028041 |
| AMEX60DDU001011211 | AMEX60DDU001011211 |
| AMEX60DDU001019918 | AMEX60DDU001019918 |
| AMEX60DDU001032626 | LOC109058100[nr] |
| AMEX60DD020846 | TSC2 |
| AMEX60DD043975 | AMEX60DD043975 |
| AMEX60DD017113 | TRAPPC2L |
| AMEX60DD036276 | EPHX1[hs] |
| AMEX60DDU001020194 | AMEX60DDU001020194 |
| AMEX60DDU001001247 | LOC102461666[nr] |
| AMEX60DDU001006048 | LOC108797154[nr] |
| AMEX60DDU001027126 | AMEX60DDU001027126 |
| AMEX60DDU001035558 | AMEX60DDU001035558 |
| AMEX60DD003461 | ST8SIA2 |
| AMEX60DD013624 | AMEX60DD013624 |
| AMEX60DD013291 | LOC115424892[nr] |
| AMEX60DD014543 | AMEX60DD014543 |
| AMEX60DD051896 | CUNH10ORF105[nr]\|C10ORF105[hs] |
| AMEX60DD008814 | AMEX60DD008814 |
| AMEX60DDU001039795 | AMEX60DDU001039795 |
| AMEX60DD002599 | TM2D2.L[nr]\|TM2D2[hs] |
| AMEX60DDU001033335 | AMEX60DDU001033335 |
| AMEX60DDU001039366 | AMEX60DDU001039366 |
| AMEX60DDU001007969 | HGFAC[nr] |
| AMEX60DDU001035394 | AMEX60DDU001035394 |
| AMEX60DD030865 | SAP30BP |
| AMEX60DDU001021178 | AMEX60DDU001021178 |
| AMEX60DD050118 | AMEX60DD050118 |

| | |
|---|---|
| AMEX60DD006436 | MPPED1 |
| AMEX60DDU001003204 | AMEX60DDU001003204 |
| AMEX60DDU001032629 | AMEX60DDU001032629 |
| AMEX60DD015364 | AMEX60DD015364 |
| AMEX60DDU001033308 | AMEX60DDU001033308 |
| AMEX60DD001118 | PEBP1 |
| AMEX60DD010680 | AMEX60DD010680 |
| AMEX60DD008290 | SLC38A1 |
| AMEX60DDU001039531 | AMEX60DDU001039531 |
| AMEX60DD054838 | ERAL1 |
| AMEX60DD023108 | AMEX60DD023108 |
| AMEX60DDU001031445 | LOC101166204[nr] |
| AMEX60DD053163 | AMEX60DD053163 |
| AMEX60DDU001024554 | UY3_18302[nr] |
| AMEX60DDU001037800 | AMEX60DDU001037800 |
| AMEX60DDU001032172 | LOC102361187[nr] |
| AMEX60DDU001034860 | AMEX60DDU001034860 |
| AMEX60DDU001018345 | AMEX60DDU001018345 |
| AMEX60DD005443 | LOC104914272[nr]\|PUM1[hs] |
| AMEX60DD047878 | AMEX60DD047878 |
| AMEX60DD009176 | TFEB |
| AMEX60DDU001007865 | LOC112545658[nr] |
| AMEX60DD030561 | LOC115473212[nr]\|ADPRM[hs] |
| AMEX60DDU001034273 | AMEX60DDU001034273 |
| AMEX60DDU001038489 | LOC106706602[nr] |
| AMEX60DDU001018631 | AMEX60DDU001018631 |
| AMEX60DD004567 | LOC100092935[nr]\|IFITM5[hs] |
| AMEX60DD026087 | AB205_0061970[nr]\|TSNARE1[hs] |
| AMEX60DDU001017542 | LOC106731856[nr] |
| AMEX60DDU001006756 | AMEX60DDU001006756 |
| AMEX60DDU001032674 | LOC110363535[nr] |
| AMEX60DDU001024707 | AMEX60DDU001024707 |
| AMEX60DDU001005770 | AMEX60DDU001005770 |
| AMEX60DD043286 | LOC107503951[nr]\|TLE1[hs] |
| AMEX60DD007078 | TMEM178B |
| AMEX60DDU001014510 | AMEX60DDU001014510 |
| AMEX60DDU001038821 | AMEX60DDU001038821 |
| AMEX60DDU001032125 | AMEX60DDU001032125 |
| AMEX60DDU001027503 | AMEX60DDU001027503 |
| AMEX60DDU001007666 | AMEX60DDU001007666 |
| AMEX60DD025200 | AMEX60DD025200 |
| AMEX60DDU001005802 | AMEX60DDU001005802 |
| AMEX60DDU001029424 | AMEX60DDU001029424 |
| AMEX60DDU001040526 | AMEX60DDU001040526 |
| AMEX60DD018045 | AMEX60DD018045 |

| | |
|---|---|
| AMEX60DD036817 | MED12 |
| AMEX60DDU001029695 | AMEX60DDU001029695 |
| AMEX60DD029621 | CSRNP2 |
| AMEX60DDU001029084 | AMEX60DDU001029084 |
| AMEX60DD040395 | TAF2 |
| AMEX60DDU001026316 | AMEX60DDU001026316 |
| AMEX60DD012918 | LOC112842973[nr] |
| AMEX60DDU001037670 | LOC102461666[nr] |
| AMEX60DD053708 | AMEX60DD053708 |
| AMEX60DDU001002252 | AMEX60DDU001002252 |
| AMEX60DD013133 | RNASEK[nr] |
| AMEX60DD040244 | AMEX60DD040244 |
| AMEX60DD027812 | LOC114652736[nr]\|ZBED9[hs] |
| AMEX60DDU001029510 | AMEX60DDU001029510 |
| AMEX60DD018491 | AMEX60DD018491 |
| AMEX60DDU001020214 | AMEX60DDU001020214 |
| AMEX60DD054314 | SUMF2 |
| AMEX60DDU001010351 | AMEX60DDU001010351 |
| AMEX60DD033442 | AMEX60DD033442 |
| AMEX60DDU001021108 | LOC111946802[nr] |
| AMEX60DD011233 | SPATA7 |
| AMEX60DDU001012565 | AMEX60DDU001012565 |
| AMEX60DD014876 | AMEX60DD014876 |
| AMEX60DDU001037993 | AMEX60DDU001037993 |
| AMEX60DDU001020802 | LOC115472519[nr] |
| AMEX60DDU001013650 | AMEX60DDU001013650 |
| AMEX60DD051084 | TNFRSF1B |
| AMEX60DD025321 | AMEX60DD025321 |
| AMEX60DDU001005755 | LOC107982642[nr] |
| AMEX60DD040108 | CIBAR1 |
| AMEX60DD005086 | ABTB2 |
| AMEX60DDU001029603 | AMEX60DDU001029603 |
| AMEX60DD006090 | ZBTB8A |
| AMEX60DD015076 | AMEX60DD015076 |
| AMEX60DD035994 | LOC103044634[nr]\|COX7A2L[hs] |
| AMEX60DDU001008044 | ZSWIM9 |
| AMEX60DD023098 | AMEX60DD023098 |
| AMEX60DD029313 | NCF4 |
| AMEX60DDU001039372 | AMEX60DDU001039372 |
| AMEX60DDU001009003 | AMEX60DDU001009003 |
| AMEX60DD012634 | RNF167 |
| AMEX60DDU001011779 | LOC113014514[nr] |
| AMEX60DDU001022542 | AMEX60DDU001022542 |
| AMEX60DDU001023024 | AMEX60DDU001023024 |
| AMEX60DDU001015205 | AMEX60DDU001015205 |

| | |
| --- | --- |
| AMEX60DDU001026865 | AMEX60DDU001026865 |
| AMEX60DD046546 | LOC102822570[nr]|ZNF182[hs] |
| AMEX60DD006470 | NUP50 |
| AMEX60DD052163 | ADK |
| AMEX60DD014642 | SEAAT5B[nr]|SLC1A7[hs] |
| AMEX60DDU001030321 | AMEX60DDU001030321 |
| AMEX60DD016847 | AMEX60DD016847 |
| AMEX60DD019269 | AMEX60DD019269 |
| AMEX60DD022172 | AMEX60DD022172 |
| AMEX60DD027392 | AMEX60DD027392 |
| AMEX60DDU001019920 | AMEX60DDU001019920 |
| AMEX60DD046749 | D5F01_LYC25363[nr] |
| AMEX60DDU001022256 | AMEX60DDU001022256 |
| AMEX60DD011109 | TECPR2 |
| AMEX60DDU001040773 | AMEX60DDU001040773 |
| AMEX60DDU001034802 | AMEX60DDU001034802 |
| AMEX60DDU001014644 | LOC114552212[nr] |
| AMEX60DD056284 | ZNF142 |
| AMEX60DD010141 | LOC115087353[nr]|ARF3[hs] |
| AMEX60DDU001011049 | AMEX60DDU001011049 |
| AMEX60DD023416 | PLXNA1 |
| AMEX60DD026168 | NOS3 |
| AMEX60DD014964 | TDRKH |
| AMEX60DDU001015793 | AMEX60DDU001015793 |
| AMEX60DDU001015310 | AMEX60DDU001015310 |
| AMEX60DD028967 | AMEX60DD028967 |
| AMEX60DD028069 | PFAS |
| AMEX60DDU001012160 | VMD2[nr] |
| AMEX60DDU001039909 | AMEX60DDU001039909 |
| AMEX60DDU001011325 | AMEX60DDU001011325 |
| AMEX60DDU001033089 | LOC101944505[nr] |
| AMEX60DD000926 | LOC115073459[nr] |
| AMEX60DDU001013472 | AMEX60DDU001013472 |
| AMEX60DDU001017582 | AMEX60DDU001017582 |
| AMEX60DDU001012022 | LOC110077393[nr] |
| AMEX60DD049124 | LOC103282659[nr] |
| AMEX60DD046098 | AMEX60DD046098 |
| AMEX60DD038901 | RETREG1 |
| AMEX60DDU001027463 | AMEX60DDU001027463 |
| AMEX60DD007867 | AMEX60DD007867 |
| AMEX60DDU001033377 | AMEX60DDU001033377 |
| AMEX60DD007516 | RINT1[nr] |
| AMEX60DDU001017928 | AMEX60DDU001017928 |
| AMEX60DDU001001056 | AMEX60DDU001001056 |
| AMEX60DD013445 | LOC115457642[nr]|PELP1[hs] |

| | |
| --- | --- |
| AMEX60DD052212 | KCNMA1 |
| AMEX60DD031408 | ENGASE |
| AMEX60DDU001040701 | LOC114150198[nr] |
| AMEX60DDU001028999 | AMEX60DDU001028999 |
| AMEX60DDU001022362 | LOC109110470[nr] |
| AMEX60DD007449 | EFCAB10 |
| AMEX60DDU001016842 | LOC112545447[nr] |
| AMEX60DD048667 | AMEX60DD048667 |
| AMEX60DDU001039107 | AMEX60DDU001039107 |
| AMEX60DDU001024002 | AMEX60DDU001024002 |
| AMEX60DD020038 | AMEX60DD020038 |
| AMEX60DDU001005891 | AMEX60DDU001005891 |
| AMEX60DDU001041591 | AMEX60DDU001041591 |
| AMEX60DD029466 | LOC115465071[nr]\|GTSF1[hs] |
| AMEX60DDU001035838 | E1301_TTI013651[nr] |
| AMEX60DD030070 | LOC101876454[nr]\|SAP30L[hs] |
| AMEX60DD000917 | LOC115635630[nr] |
| AMEX60DD052167 | AMEX60DD052167 |
| AMEX60DD038853 | OTULIN |
| AMEX60DDU001034734 | AMEX60DDU001034734 |
| AMEX60DDU001007519 | ZNF507 |
| AMEX60DDU001042118 | AMEX60DDU001042118 |
| AMEX60DDU001030602 | AMEX60DDU001030602 |
| AMEX60DDU001024175 | LOC115396492[nr] |
| AMEX60DD045717 | AMEX60DD045717 |
| AMEX60DD019599 | ZYG11B |
| AMEX60DD007394 | LOC115075160[nr]\|CTSS[hs] |
| AMEX60DD001690 | NCBP2[nr] |
| AMEX60DDU001028137 | AMEX60DDU001028137 |
| AMEX60DD043657 | GC |
| AMEX60DD014188 | AMEX60DD014188 |
| AMEX60DD016590 | AMEX60DD016590 |
| AMEX60DD002037 | XRN1 |
| AMEX60DD025407 | HNRNPUL2[nr] |
| AMEX60DDU001021170 | N300_12895[nr] |
| AMEX60DDU001041694 | AMEX60DDU001041694 |
| AMEX60DD034757 | DTD1 |
| AMEX60DDU001006348 | AMEX60DDU001006348 |
| AMEX60DDU001035801 | AMEX60DDU001035801 |
| AMEX60DD006886 | DR999_PMT17150[nr]\|WASHC1[hs] |
| AMEX60DDU001038978 | AMEX60DDU001038978 |
| AMEX60DD000202 | AMEX60DD000202 |
| AMEX60DDU001039216 | AMEX60DDU001039216 |
| AMEX60DDU001033234 | AMEX60DDU001033234 |
| AMEX60DD050885 | AMEX60DD050885 |

| | |
| --- | --- |
| AMEX60DDU001004125 | AMEX60DDU001004125 |
| AMEX60DDU001023618 | AMEX60DDU001023618 |
| AMEX60DDU001003321 | AMEX60DDU001003321 |
| AMEX60DD050934 | LP2[nr]\|LCN15[hs] |
| AMEX60DD012618 | AMEX60DD012618 |
| AMEX60DDU001022744 | AMEX60DDU001022744 |
| AMEX60DDU001039136 | AMEX60DDU001039136 |
| AMEX60DDU001029922 | AMEX60DDU001029922 |
| AMEX60DDU001035409 | AMEX60DDU001035409 |
| AMEX60DDU001014600 | AMEX60DDU001014600 |
| AMEX60DDU001026998 | AMEX60DDU001026998 |
| AMEX60DDU001034224 | AMEX60DDU001034224 |
| AMEX60DD050945 | AMEX60DD050945 |
| AMEX60DD012012 | LOC104048495[nr]\|PACS2[hs] |
| AMEX60DDU001021690 | AMEX60DDU001021690 |
| AMEX60DD009946 | PDK2 |
| AMEX60DDU001004053 | AMEX60DDU001004053 |
| AMEX60DD043549 | LIN54 |
| AMEX60DD032052 | MAN2B1 |
| AMEX60DD051966 | SNCG |
| AMEX60DD046225 | ATRN |
| AMEX60DDU001017141 | AMEX60DDU001017141 |
| AMEX60DDU001036338 | LOC102461666[nr] |
| AMEX60DDU001003482 | ROHU_014110[nr] |
| AMEX60DDU001002232 | AMEX60DDU001002232 |
| AMEX60DD013639 | POLRMT[hs] |
| AMEX60DD037095 | AMEX60DD037095 |
| AMEX60DD009624 | LOC113455144[nr]\|ZNF135[hs] |
| AMEX60DD015148 | SF3B4 |
| AMEX60DDU001030224 | AMEX60DDU001030224 |
| AMEX60DDU001015836 | AMEX60DDU001015836 |
| AMEX60DDU001007524 | LOC114552212[nr] |
| AMEX60DDU001002335 | LOC107111958[nr] |
| AMEX60DD030191 | AMEX60DD030191 |
| AMEX60DDU001013567 | AMEX60DDU001013567 |
| AMEX60DD036498 | AMEX60DD036498 |
| AMEX60DD002511 | LOC115092685[nr]\|GGH[hs] |
| AMEX60DDU001000624 | LOC106705818[nr]\|GTF2IRD2B[hs] |
| AMEX60DD055848 | FMNL2 |
| AMEX60DDU001004503 | LOC115090287[nr] |
| AMEX60DDU001025207 | LOC107585294[nr] |
| AMEX60DDU001018732 | AMEX60DDU001018732 |
| AMEX60DDU001006691 | LOC102461666[nr] |
| AMEX60DD045388 | ACSL1.S[nr]\|ACSL1[hs] |
| AMEX60DDU001038035 | AMEX60DDU001038035 |

| | |
|---|---|
| AMEX60DDU001005251 | FD755_020158[nr]\|LOC340211[hs] |
| AMEX60DD011040 | TDRD9 |
| AMEX60DDU001036081 | AMEX60DDU001036081 |
| AMEX60DD015050 | RPS27[nr] |
| AMEX60DDU001021435 | AMEX60DDU001021435 |
| AMEX60DD013165 | LOC102793144[nr]\|GIN1[hs] |
| AMEX60DD010255 | PCGF2 |
| AMEX60DD021897 | OTUD1[nr] |
| AMEX60DDU001018076 | AMEX60DDU001018076 |
| AMEX60DDU001013317 | AMEX60DDU001013317 |
| AMEX60DD017810 | TRADD |
| AMEX60DDU001036938 | AMEX60DDU001036938 |
| AMEX60DDU001008220 | PLEKHJ1 |
| AMEX60DDU001021871 | AMEX60DDU001021871 |
| AMEX60DDU001039598 | AMEX60DDU001039598 |
| AMEX60DD005988 | LOC115134013[nr] |
| AMEX60DD014684 | ANGPTL4 |
| AMEX60DDU001038867 | AMEX60DDU001038867 |
| AMEX60DD002033 | GK5 |
| AMEX60DDU001028008 | AMEX60DDU001028008 |
| AMEX60DDU001016014 | AMEX60DDU001016014 |
| AMEX60DD032212 | AMEX60DD032212 |
| AMEX60DDU001006881 | AMEX60DDU001006881 |
| AMEX60DDU001012124 | LOC112545447[nr] |
| AMEX60DD009594 | AMEX60DD009594 |
| AMEX60DD009941 | LOC111944579[nr]\|PPP1R9B[hs] |
| AMEX60DD028401 | BOLA2B[nr]\|BOLA2[hs] |
| AMEX60DD030440 | TCF20 |
| AMEX60DD019883 | AMEX60DD019883 |
| AMEX60DD009261 | SLC12A6 |
| AMEX60DD032599 | OST4[nr]\|HCG23722[hs] |
| AMEX60DDU001013828 | AMEX60DDU001013828 |
| AMEX60DD020130 | LOC114789635[nr]\|ZNF658[hs] |
| AMEX60DD013363 | LOC115078162[nr]\|P2RY4[hs] |
| AMEX60DDU001007107 | AMEX60DDU001007107 |
| AMEX60DDU001019701 | LOC113746826[nr] |
| AMEX60DDU001030641 | AMEX60DDU001030641 |
| AMEX60DDU001029234 | AMEX60DDU001029234 |
| AMEX60DDU001029356 | AMEX60DDU001029356 |
| AMEX60DDU001014445 | AMEX60DDU001014445 |
| AMEX60DD044655 | INTS12[nr] |
| AMEX60DDU001008776 | AMEX60DDU001008776 |
| AMEX60DDU001010755 | AMEX60DDU001010755 |
| AMEX60DD005904 | OSCP1 |
| AMEX60DD054348 | AMEX60DD054348 |

| | |
| --- | --- |
| AMEX60DD056743 | AMEX60DD056743 |
| AMEX60DDU001016490 | LOC102462795[nr] |
| AMEX60DDU001023272 | LOC106702273[nr] |
| AMEX60DD046522 | ZNF300[nr]\|ZNF268[hs] |
| AMEX60DDU001014097 | AMEX60DDU001014097 |
| AMEX60DDU001015273 | VMD2[nr] |
| AMEX60DD051225 | AMEX60DD051225 |
| AMEX60DD013908 | AMEX60DD013908 |
| AMEX60DD053214 | LOC100036900[nr] |
| AMEX60DD002415 | LOC114644086[nr] |
| AMEX60DD048866 | AMEX60DD048866 |
| AMEX60DDU001020341 | AMEX60DDU001020341 |
| AMEX60DD003695 | PARPI_0014716[nr] |
| AMEX60DDU001007579 | AMEX60DDU001007579 |
| AMEX60DD032693 | OTOF |
| AMEX60DDU001022678 | AMEX60DDU001022678 |
| AMEX60DD052581 | TNKS2 |
| AMEX60DDU001036469 | AMEX60DDU001036469 |
| AMEX60DDU001011805 | AMEX60DDU001011805 |
| AMEX60DDU001003173 | LOC112543511[nr] |
| AMEX60DD015558 | PARD6A |
| AMEX60DD023911 | DR999_PMT05158[nr]\|ARL6IP5[hs] |
| AMEX60DD009352 | IGX[nr] |
| AMEX60DD004474 | AMEX60DD004474 |
| AMEX60DDU001032806 | AMEX60DDU001032806 |
| AMEX60DD048036 | NCK2 |
| AMEX60DDU001039841 | AMEX60DDU001039841 |
| AMEX60DDU001033831 | LOC112845741[nr] |
| AMEX60DD006097 | RBBP4 |
| AMEX60DDU001010701 | AMEX60DDU001010701 |
| AMEX60DDU001024572 | LOC102461666[nr] |
| AMEX60DD039457 | LOC102461666[nr] |
| AMEX60DDU001027050 | AMEX60DDU001027050 |
| AMEX60DDU001028709 | AMEX60DDU001028709 |
| AMEX60DDU001013488 | AMEX60DDU001013488 |
| AMEX60DDU001035786 | AMEX60DDU001035786 |
| AMEX60DDU001010857 | LOC115384260[nr] |
| AMEX60DDU001022645 | AMEX60DDU001022645 |
| AMEX60DD019591 | AMEX60DD019591 |
| AMEX60DDU001010772 | SLTM[nr] |
| AMEX60DD020568 | AMEX60DD020568 |
| AMEX60DD009002 | MAPKAPK2[nr] |
| AMEX60DD046535 | PRDM9 |
| AMEX60DDU001026623 | LOC102461666[nr] |
| AMEX60DDU001023894 | AMEX60DDU001023894 |

| | |
| --- | --- |
| AMEX60DD005816 | AKIRIN1.S[nr]\|AKIRIN1[hs] |
| AMEX60DD033569 | DPX16_9183[nr] |
| AMEX60DDU001021895 | AMEX60DDU001021895 |
| AMEX60DD005125 | AMEX60DD005125 |
| AMEX60DD043929 | GNE.L[nr]\|GNE[hs] |
| AMEX60DD036460 | LOC103765848[nr] |
| AMEX60DDU001041329 | AMEX60DDU001041329 |
| AMEX60DD037124 | AMEX60DD037124 |
| AMEX60DD044428 | ZNF462 |
| AMEX60DD040663 | LOC115460466[nr] |
| AMEX60DD001069 | NUP133[nr]\|ACTC1[hs] |
| AMEX60DDU001011682 | AMEX60DDU001011682 |
| AMEX60DD027187 | TPX2 |
| AMEX60DDU001019628 | XELAEV_18026834MG[nr] |
| AMEX60DDU001012474 | CTNND1[nr] |
| AMEX60DD019184 | STXBP3 |
| AMEX60DD029164 | LOC108800048[nr]\|ZFP1[hs] |
| AMEX60DD016670 | Y1Q_0009440[nr] |
| AMEX60DD047546 | DPT.S[nr]\|DPT[hs] |
| AMEX60DDU001011653 | AMEX60DDU001011653 |
| AMEX60DD044426 | RAD23B |
| AMEX60DDU001019106 | RTL1[hs] |
| AMEX60DDU001026047 | AMEX60DDU001026047 |
| AMEX60DD055847 | LOC104348937[nr] |
| AMEX60DDU001040136 | AMEX60DDU001040136 |
| AMEX60DD001247 | ACTR1B |
| AMEX60DDU001011501 | AMEX60DDU001011501 |
| AMEX60DD052880 | ARMH3 |
| AMEX60DDU001008205 | LOC101942723[nr] |
| AMEX60DD001375 | AMEX60DD001375 |
| AMEX60DDU001042089 | AMEX60DDU001042089 |
| AMEX60DD055865 | NMI |
| AMEX60DDU001025682 | AMEX60DDU001025682 |
| AMEX60DD029435 | HDAC7 |
| AMEX60DDU001031319 | AMEX60DDU001031319 |
| AMEX60DD027196 | TTLL9 |
| AMEX60DDU001038197 | VMD2[nr] |
| AMEX60DDU001015829 | LOC106705246[nr] |
| AMEX60DDU001007877 | AMEX60DDU001007877 |
| AMEX60DDU001038226 | LOC116153375[nr] |
| AMEX60DDU001023403 | AMEX60DDU001023403 |
| AMEX60DD051585 | LOC108783990[nr]\|HES5[hs] |
| AMEX60DDU001002741 | AMEX60DDU001002741 |
| AMEX60DD006017 | RIMS3 |
| AMEX60DD030387 | CADR_000025730[nr]\|LCP2[hs] |

| | |
| --- | --- |
| AMEX60DDU001032012 | AMEX60DDU001032012 |
| AMEX60DD052506 | PCDH15 |
| AMEX60DD044078 | MMRN1 |
| AMEX60DDU001000440 | AMEX60DDU001000440 |
| AMEX60DDU001011360 | AMEX60DDU001011360 |
| AMEX60DDU001014508 | AMEX60DDU001014508 |
| AMEX60DDU001040185 | AMEX60DDU001040185 |
| AMEX60DDU001029804 | AMEX60DDU001029804 |
| AMEX60DD020064 | LOC106569600[nr] |
| AMEX60DD036141 | LOC103791393[nr]\|RAB3GAP2[hs] |
| AMEX60DDU001030315 | AMEX60DDU001030315 |
| AMEX60DD006367 | LOC104484418[nr]\|ADAMTS20[hs] |
| AMEX60DDU001004668 | AMEX60DDU001004668 |
| AMEX60DD049008 | AMEX60DD049008 |
| AMEX60DDU001022993 | AMEX60DDU001022993 |
| AMEX60DD049146 | MRPS31 |
| AMEX60DD000800 | AMEX60DD000800 |
| AMEX60DDU001003919 | AMEX60DDU001003919 |
| AMEX60DDU001032102 | AMEX60DDU001032102 |
| AMEX60DDU001036131 | NYAP2 |
| AMEX60DDU001033075 | LOC112547415[nr] |
| AMEX60DDU001020079 | AMEX60DDU001020079 |
| AMEX60DDU001012932 | AMEX60DDU001012932 |
| AMEX60DDU001016919 | AMEX60DDU001016919 |
| AMEX60DD044005 | EOD39_3890[nr]\|HERC5[hs] |
| AMEX60DDU001011956 | AMEX60DDU001011956 |
| AMEX60DD024939 | AMEX60DD024939 |
| AMEX60DD029486 | HOXC3[nr]\|HOXD3[hs] |
| AMEX60DD046788 | SIK1 |
| AMEX60DDU001023105 | SH_R122_JSM5CED3F[nr] |
| AMEX60DD032653 | LOC102352142[nr]\|IRGC[hs] |
| AMEX60DDU001038722 | LOC101166204[nr] |
| AMEX60DDU001025299 | AMEX60DDU001025299 |
| AMEX60DDU001010681 | AMEX60DDU001010681 |
| AMEX60DDU001032893 | AMEX60DDU001032893 |
| AMEX60DD017613 | FAAP24 |
| AMEX60DDU001001173 | LOC115460610[nr]\|DUOXA1[hs] |
| AMEX60DD024010 | TIMP4 |
| AMEX60DDU001025212 | AMEX60DDU001025212 |
| AMEX60DD007864 | LOC102934530[nr] |
| AMEX60DDU001011881 | AMEX60DDU001011881 |
| AMEX60DDU001001712 | AMEX60DDU001001712 |
| AMEX60DD053875 | DDX6 |
| AMEX60DD000028 | KDM6B[nr] |
| AMEX60DDU001018130 | LOC112842973[nr] |

| | |
|---|---|
| AMEX60DDU001016727 | WDR3[nr] |
| AMEX60DD018674 | LOC106594385[nr]\|LOC90346[hs] |
| AMEX60DDU001018165 | AMEX60DDU001018165 |
| AMEX60DDU001018547 | LOC115088534[nr]\|HARBI1[hs] |
| AMEX60DDU001001789 | AMEX60DDU001001789 |
| AMEX60DDU001021304 | AMEX60DDU001021304 |
| AMEX60DD007474 | CBLL1 |
| AMEX60DDU001006560 | AMEX60DDU001006560 |
| AMEX60DDU001014001 | AMEX60DDU001014001 |
| AMEX60DDU001023401 | AMEX60DDU001023401 |
| AMEX60DDU001012277 | LOC111559199[nr] |
| AMEX60DDU001015080 | AMEX60DDU001015080 |
| AMEX60DD036829 | LOC110521102[nr] |
| AMEX60DD023539 | RAD18 |
| AMEX60DD056567 | LOC114789697[nr]\|ZNF16[hs] |
| AMEX60DD018272 | AMEX60DD018272 |
| AMEX60DDU001041164 | AMEX60DDU001041164 |
| AMEX60DDU001017891 | AMEX60DDU001017891 |
| AMEX60DDU001024778 | AMEX60DDU001024778 |
| AMEX60DDU001030032 | LOC108714956[nr] |
| AMEX60DDU001028516 | AMEX60DDU001028516 |
| AMEX60DDU001036256 | AMEX60DDU001036256 |
| AMEX60DD039100 | AMEX60DD039100 |
| AMEX60DDU001010304 | AMEX60DDU001010304 |
| AMEX60DDU001029061 | AMEX60DDU001029061 |
| AMEX60DDU001032513 | AMEX60DDU001032513 |
| AMEX60DD055639 | DPX16_21124[nr] |
| AMEX60DD044072 | CCSER1 |
| AMEX60DDU001025039 | LOC108784099[nr]\|HARBI1[hs] |
| AMEX60DD032677 | AMEX60DD032677 |
| AMEX60DDU001035037 | AMEX60DDU001035037 |
| AMEX60DDU001021485 | AMEX60DDU001021485 |
| AMEX60DD012260 | LOC106611264[nr]\|LOC100130876[hs] |
| AMEX60DDU001015213 | AMEX60DDU001015213 |
| AMEX60DDU001027879 | AMEX60DDU001027879 |
| AMEX60DD029058 | PFDN1 |
| AMEX60DDU001019212 | LOC112543511[nr] |
| AMEX60DDU001029367 | AMEX60DDU001029367 |
| AMEX60DD015330 | AMEX60DD015330 |
| AMEX60DD019357 | AMEX60DD019357 |
| AMEX60DD002158 | IRS1 |
| AMEX60DDU001004284 | AMEX60DDU001004284 |
| AMEX60DDU001017906 | AMEX60DDU001017906 |
| AMEX60DD047542 | MPC2 |
| AMEX60DDU001033447 | AMEX60DDU001033447 |

| | |
|---|---|
| AMEX60DD034911 | AMEX60DD034911 |
| AMEX60DDU001037414 | AMEX60DDU001037414 |
| AMEX60DDU001020864 | D4764_04G0009950[nr] |
| AMEX60DD009145 | AMEX60DD009145 |
| AMEX60DDU001037376 | AMEX60DDU001037376 |
| AMEX60DD012884 | AMEX60DD012884 |
| AMEX60DD018687 | AMEX60DD018687 |
| AMEX60DDU001008380 | AMEX60DDU001008380 |
| AMEX60DDU001018486 | LOC115472519[nr] |
| AMEX60DD013757 | AMEX60DD013757 |
| AMEX60DDU001039408 | LOC106570402[nr] |
| AMEX60DD021868 | LOC104016228[nr]\|SELENOO[hs] |
| AMEX60DDU001040617 | AMEX60DDU001040617 |
| AMEX60DD052406 | RASSF4 |
| AMEX60DDU001029401 | LOC115087034[nr] |
| AMEX60DDU001004859 | LOC108696565[nr] |
| AMEX60DDU001040833 | AMEX60DDU001040833 |
| AMEX60DDU001004335 | AMEX60DDU001004335 |
| AMEX60DDU001000727 | AMEX60DDU001000727 |
| AMEX60DD042456 | AMEX60DD042456 |
| AMEX60DD047065 | ILDR1 |
| AMEX60DDU001003169 | AMEX60DDU001003169 |
| AMEX60DDU001005758 | UY3_00202[nr] |
| AMEX60DD001861 | GMPS |
| AMEX60DDU001002298 | AMEX60DDU001002298 |
| AMEX60DD016190 | AMEX60DD016190 |
| AMEX60DD017295 | AMEX60DD017295 |
| AMEX60DD018989 | AMEX60DD018989 |
| AMEX60DD021164 | AMEX60DD021164 |
| AMEX60DD043612 | AB205_0043630[nr]\|ZNF12[hs] |
| AMEX60DD017480 | AMEX60DD017480 |
| AMEX60DDU001023537 | AMEX60DDU001023537 |
| AMEX60DDU001012044 | LOC106702273[nr] |
| AMEX60DD029030 | GFPT2 |
| AMEX60DD016289 | SPIB |
| AMEX60DDU001021712 | AMEX60DDU001021712 |
| AMEX60DD003779 | LOC112546943[nr] |
| AMEX60DDU001033672 | RTL1[hs] |
| AMEX60DDU001018605 | AMEX60DDU001018605 |
| AMEX60DDU001019549 | LOC101944505[nr] |
| AMEX60DDU001011132 | AMEX60DDU001011132 |
| AMEX60DD010313 | MIEN1[nr] |
| AMEX60DDU001036768 | AMEX60DDU001036768 |
| AMEX60DDU001024930 | AMEX60DDU001024930 |
| AMEX60DD021062 | AMEX60DD021062 |

| | |
|---|---|
| AMEX60DD024966 | AMEX60DD024966 |
| AMEX60DD045223 | AMEX60DD045223 |
| AMEX60DD053701 | AMEX60DD053701 |
| AMEX60DDU001025550 | AMEX60DDU001025550 |
| AMEX60DD038861 | AMEX60DD038861 |
| AMEX60DDU001026050 | LOC102461666[nr] |
| AMEX60DDU001004208 | AMEX60DDU001004208 |
| AMEX60DD023860 | KCTD6 |
| AMEX60DD035238 | LOC115465792[nr]\|ADPGK[hs] |
| AMEX60DD035238 | XB5992952.L[PROVISIONAL:ADPGK][nr]\|ADPGK[hs] |
| AMEX60DDU001017497 | UY3_15155[nr] |
| AMEX60DDU001024046 | AMEX60DDU001024046 |
| AMEX60DDU001009555 | AMEX60DDU001009555 |
| AMEX60DD029005 | AMEX60DD029005 |
| AMEX60DD008371 | HCFC2 |
| AMEX60DD017811 | AMEX60DD017811 |
| AMEX60DD039483 | GREB1L |
| AMEX60DDU001034231 | ORF2P[nr] |
| AMEX60DDU001019169 | AMEX60DDU001019169 |
| AMEX60DDU001026520 | AMEX60DDU001026520 |
| AMEX60DDU001040973 | PIGA |
| AMEX60DD026329 | LOC115083948[nr]\|ZNF3[hs] |
| AMEX60DD048012 | GCC2 |
| AMEX60DD010066 | DNAJC7 |
| AMEX60DD037140 | ASZ78_016737[nr]\|IRS1[hs] |
| AMEX60DDU001004469 | LOC115093877[nr] |
| AMEX60DD021887 | PRTFDC1 |
| AMEX60DDU001037636 | AMEX60DDU001037636 |
| AMEX60DD030314 | CCNG1[hs] |
| AMEX60DD004051 | TMEM266 |
| AMEX60DD028548 | LOC104480105[nr]\|PHF20[hs] |
| AMEX60DD025954 | AMEX60DD025954 |
| AMEX60DD022378 | LOC115084272[nr]\|PON1[hs] |
| AMEX60DDU001029769 | AMEX60DDU001029769 |
| AMEX60DDU001004725 | AMEX60DDU001004725 |
| AMEX60DD013500 | RPS15 |
| AMEX60DD007755 | SCYL2 |
| AMEX60DD047635 | USP9X |
| AMEX60DDU001020400 | LOC102354552[nr] |
| AMEX60DD004670 | SAAL1 |
| AMEX60DDU001012072 | AMEX60DDU001012072 |
| AMEX60DDU001009323 | AMEX60DDU001009323 |
| AMEX60DD023035 | AMEX60DD023035 |
| AMEX60DD039534 | AMEX60DD039534 |
| AMEX60DDU001019895 | AMEX60DDU001019895 |

| | |
|---|---|
| AMEX60DDU001003602 | NCAM[nr]\|NCAM1[hs] |
| AMEX60DDU001036143 | AMEX60DDU001036143 |
| AMEX60DDU001002368 | MAST3 |
| AMEX60DDU001031511 | AMEX60DDU001031511 |
| AMEX60DDU001027466 | AMEX60DDU001027466 |
| AMEX60DD008490 | LOC115080640[nr]\|ZNF282[hs] |
| AMEX60DDU001030127 | LOC108714198[nr]\|AK5[hs] |
| AMEX60DDU001029292 | AMEX60DDU001029292 |
| AMEX60DD041038 | ROHU_023410[nr] |
| AMEX60DD031140 | AMEX60DD031140 |
| AMEX60DDU001010849 | AMEX60DDU001010849 |
| AMEX60DDU001033175 | AMEX60DDU001033175 |
| AMEX60DD004285 | ZFAND6 |
| AMEX60DD053248 | ENO4 |
| AMEX60DD033514 | AMEX60DD033514 |
| AMEX60DD038882 | LOC108697507[nr] |
| AMEX60DD011267 | NDUFB1 |
| AMEX60DDU001025585 | AMEX60DDU001025585 |
| AMEX60DDU001009302 | DPX16_18210[nr] |
| AMEX60DDU001013406 | MRPS25 |
| AMEX60DD000339 | AMEX60DD000339 |
| AMEX60DD006279 | MOV10L1 |
| AMEX60DD015522 | FD754_023869[nr]\|LOC340211[hs] |
| AMEX60DDU001026556 | AMEX60DDU001026556 |
| AMEX60DDU001013324 | AMEX60DDU001013324 |
| AMEX60DD053349 | LOC100130764[hs] |
| AMEX60DDU001035190 | AMEX60DDU001035190 |
| AMEX60DD050367 | FUBP3 |
| AMEX60DD032589 | AMEX60DD032589 |
| AMEX60DDU001038310 | AMEX60DDU001038310 |
| AMEX60DD029240 | AMEX60DD029240 |
| AMEX60DDU001012020 | AMEX60DDU001012020 |
| AMEX60DDU001004629 | AMEX60DDU001004629 |
| AMEX60DDU001028320 | AMEX60DDU001028320 |
| AMEX60DD054494 | CUX1 |
| AMEX60DD003713 | TMOD3[nr] |
| AMEX60DDU001032709 | LOC115015101[nr] |
| AMEX60DDU001005186 | PARPI_0008722[nr] |
| AMEX60DD038220 | NDUFV2 |
| AMEX60DD049260 | MEDAG |
| AMEX60DD022415 | AMEX60DD022415 |
| AMEX60DDU001019306 | LOC111606787[nr]\|ENV[hs] |
| AMEX60DD032791 | KIF13B |
| AMEX60DD022950 | LOC114789635[nr]\|ZNF658[hs] |
| AMEX60DDU001017448 | AMEX60DDU001017448 |

| | |
|---|---|
| AMEX60DDU001030900 | AMEX60DDU001030900 |
| AMEX60DDU001019981 | AMEX60DDU001019981 |
| AMEX60DD007097 | PATL1 |
| AMEX60DDU001008237 | AMEX60DDU001008237 |
| AMEX60DDU001036490 | AMEX60DDU001036490 |
| AMEX60DDU001005262 | AMEX60DDU001005262 |
| AMEX60DDU001012232 | AMEX60DDU001012232 |
| AMEX60DDU001029660 | LOC112434564[nr] |
| AMEX60DD055746 | AMEX60DD055746 |
| AMEX60DD014741 | CTSS |
| AMEX60DD037048 | LOC112119268[nr]\|LNX2[hs] |
| AMEX60DD054422 | LOC115456823[nr]\|POR[hs] |
| AMEX60DDU001014617 | AMEX60DDU001014617 |
| AMEX60DDU001023283 | AMEX60DDU001023283 |
| AMEX60DD022193 | LOC112843268[nr]\|RTL1[hs] |
| AMEX60DD031508 | AMEX60DD031508 |
| AMEX60DD005969 | ZNF706 |
| AMEX60DDU001008723 | LOC106732794[nr] |
| AMEX60DDU001003347 | AMEX60DDU001003347 |
| AMEX60DD051573 | LOC115456767[nr]\|KLHL21[hs] |
| AMEX60DD001940 | WWTR1 |
| AMEX60DDU001001350 | AMEX60DDU001001350 |
| AMEX60DD021302 | OJAV_G00236990[nr] |
| AMEX60DD000938 | LOC115077192[nr] |
| AMEX60DD014802 | SEMA6C[nr]\|SEMA6D[hs] |
| AMEX60DD013541 | AMEX60DD013541 |
| AMEX60DD051622 | AMEX60DD051622 |
| AMEX60DDU001041055 | AMEX60DDU001041055 |
| AMEX60DD002655 | LIMS2 |
| AMEX60DD046267 | DPX16_21895[nr]\|ZNF638[hs] |
| AMEX60DD042486 | ZCCHC9 |
| AMEX60DD002723 | AMEX60DD002723 |
| AMEX60DDU001038323 | XELAEV_18017926MG[nr] |
| AMEX60DD033628 | COX7A2.S[nr]\|COX7A2[hs] |
| AMEX60DD055336 | LOC115474743[nr] |
| AMEX60DDU001004275 | AMEX60DDU001004275 |
| AMEX60DD011100 | CDC42BPB |
| AMEX60DD015729 | PARPI_0005656[nr] |
| AMEX60DD019233 | MSH4 |
| AMEX60DDU001013386 | AMEX60DDU001013386 |
| AMEX60DDU001039927 | AMEX60DDU001039927 |
| AMEX60DDU001017289 | AMEX60DDU001017289 |
| AMEX60DDU001025414 | AMEX60DDU001025414 |
| AMEX60DD000998 | AMEX60DD000998 |
| AMEX60DDU001036406 | LOC115090287[nr] |

| | |
|---|---|
| AMEX60DD015085 | TDRD10 |
| AMEX60DDU001008635 | AMEX60DDU001008635 |
| AMEX60DD016741 | AMEX60DD016741 |
| AMEX60DD001480 | LLAP_10202[nr]\|RNPEPL1[hs] |
| AMEX60DDU001012529 | AMEX60DDU001012529 |
| AMEX60DDU001009061 | AMEX60DDU001009061 |
| AMEX60DDU001008862 | LOC109644034[nr] |
| AMEX60DD015465 | DR999_PMT17608[nr]\|CCDC102A[hs] |
| AMEX60DDU001001098 | AMEX60DDU001001098 |
| AMEX60DDU001033240 | LOC115081112[nr] |
| AMEX60DD030967 | MYCBPAP |
| AMEX60DD050126 | LOC114789697[nr]\|ZNF436[hs] |
| AMEX60DD014666 | AMEX60DD014666 |
| AMEX60DD052022 | NRG3 |
| AMEX60DDU001007724 | AMEX60DDU001007724 |
| AMEX60DD002379 | AMEX60DD002379 |
| AMEX60DD050951 | ALAD |
| AMEX60DD054183 | GTF2I |
| AMEX60DD042001 | AMEX60DD042001 |
| AMEX60DD040397 | AMEX60DD040397 |
| AMEX60DD056731 | LOC114789697[nr] |
| AMEX60DD022270 | LOC114607801[nr]\|ACADS[hs] |
| AMEX60DDU001023950 | AMEX60DDU001023950 |
| AMEX60DDU001031045 | AMEX60DDU001031045 |
| AMEX60DD046724 | N/A |
| AMEX60DD009465 | SUPT16H |
| AMEX60DDU001000851 | LOC115094109[nr]\|HARBI1[hs] |
| AMEX60DDU001038905 | LOC115090287[nr] |
| AMEX60DD050389 | LAMC3 |
| AMEX60DDU001002193 | AMEX60DDU001002193 |
| AMEX60DDU001009836 | AMEX60DDU001009836 |
| AMEX60DDU001039383 | GSONMT00035927001[nr] |
| AMEX60DDU001040774 | AMEX60DDU001040774 |
| AMEX60DDU001011074 | AMEX60DDU001011074 |
| AMEX60DD026238 | GLYR1 |
| AMEX60DDU001039997 | AMEX60DDU001039997 |
| AMEX60DDU001015353 | AMEX60DDU001015353 |
| AMEX60DDU001004356 | AMEX60DDU001004356 |
| AMEX60DDU001021149 | AMEX60DDU001021149 |
| AMEX60DD003409 | AMEX60DD003409 |
| AMEX60DD053430 | LOC114789635[nr]\|ZNF850[hs] |
| AMEX60DD012107 | ERH |
| AMEX60DDU001015807 | DHX36.S[nr] |
| AMEX60DD042330 | AMEX60DD042330 |
| AMEX60DD011479 | AMEX60DD011479 |

| | |
|---|---|
| AMEX60DDU001004033 | AMEX60DDU001004033 |
| AMEX60DDU001035355 | AMEX60DDU001035355 |
| AMEX60DDU001019311 | TMA16 |
| AMEX60DD038567 | KIAA0319 |
| AMEX60DD002205 | AMEX60DD002205 |
| AMEX60DD002941 | TCIM |
| AMEX60DD045692 | AMEX60DD045692 |
| AMEX60DDU001014042 | AMEX60DDU001014042 |
| AMEX60DD009279 | AMEX60DD009279 |
| AMEX60DD018454 | AMEX60DD018454 |
| AMEX60DDU001014685 | LOC107982642[nr] |
| AMEX60DD023865 | AMEX60DD023865 |
| AMEX60DD031818 | AMEX60DD031818 |
| AMEX60DDU001032404 | DPX16_23792[nr] |
| AMEX60DDU001035718 | UBE2Z.S[nr]\|UBE2Z[hs] |
| AMEX60DD012203 | HECTD1 |
| AMEX60DDU001024849 | LOC107575093[nr] |
| AMEX60DDU001037807 | AMEX60DDU001037807 |
| AMEX60DD047903 | AMEX60DD047903 |
| AMEX60DDU001019770 | LOC115088534[nr]\|HARBI1[hs] |
| AMEX60DD027376 | DOK5 |
| AMEX60DDU001015880 | AMEX60DDU001015880 |
| AMEX60DDU001028859 | AMEX60DDU001028859 |
| AMEX60DD047041 | AMEX60DD047041 |
| AMEX60DDU001029538 | AMEX60DDU001029538 |
| AMEX60DDU001019813 | AMEX60DDU001019813 |
| AMEX60DDU001021072 | AMEX60DDU001021072 |
| AMEX60DDU001015346 | LOC102461666[nr] |
| AMEX60DDU001032492 | AMEX60DDU001032492 |
| AMEX60DDU001024711 | LOC102461666[nr] |
| AMEX60DD010265 | AMEX60DD010265 |
| AMEX60DDU001005639 | ZNF385A |
| AMEX60DDU001039862 | AMEX60DDU001039862 |
| AMEX60DDU001025629 | AMEX60DDU001025629 |
| AMEX60DD042034 | MRPS30 |
| AMEX60DDU001029860 | AMEX60DDU001029860 |
| AMEX60DD011306 | TRIP11 |
| AMEX60DDU001039421 | AMEX60DDU001039421 |
| AMEX60DDU001029457 | AMEX60DDU001029457 |
| AMEX60DD002202 | LOC104487261[nr]\|KIF1A[hs] |
| AMEX60DDU001001629 | AMEX60DDU001001629 |
| AMEX60DDU001009574 | GLA |
| AMEX60DD023129 | AMEX60DD023129 |
| AMEX60DD053543 | AMEX60DD053543 |
| AMEX60DDU001033430 | AMEX60DDU001033430 |

| | |
| --- | --- |
| AMEX60DD012400 | AMEX60DD012400 |
| AMEX60DDU001031773 | AMEX60DDU001031773 |
| AMEX60DDU001015827 | AMEX60DDU001015827 |
| AMEX60DD002236 | FARP2[nr] |
| AMEX60DD022920 | LOC108802514[nr]\|ZNF268[hs] |
| AMEX60DD010351 | GABBR1.L[nr] |
| AMEX60DD029271 | JOSD1 |
| AMEX60DDU001014058 | AMEX60DDU001014058 |
| AMEX60DDU001015332 | AMEX60DDU001015332 |
| AMEX60DDU001025496 | AMEX60DDU001025496 |
| AMEX60DD015983 | AMEX60DD015983 |
| AMEX60DDU001021786 | LOC109200410[nr]\|LOC105373926[hs] |
| AMEX60DDU001005757 | AMEX60DDU001005757 |
| AMEX60DD056016 | LOC104083792[nr]\|HTR5A[hs] |
| AMEX60DD015615 | WDR59 |
| AMEX60DD036351 | KCNK17 |
| AMEX60DDU001030022 | AMEX60DDU001030022 |
| AMEX60DDU001033784 | AMEX60DDU001033784 |
| AMEX60DDU001021466 | AMEX60DDU001021466 |
| AMEX60DD043033 | AMEX60DD043033 |
| AMEX60DDU001018927 | AMEX60DDU001018927 |
| AMEX60DDU001016126 | PARPI_0029582[nr]\|CLUH[hs] |
| AMEX60DDU001037207 | LOC114430585[nr] |
| AMEX60DDU001007622 | AMEX60DDU001007622 |
| AMEX60DD004270 | AMEX60DD004270 |
| AMEX60DD030537 | LOC108702856[nr] |
| AMEX60DDU001011024 | AMEX60DDU001011024 |
| AMEX60DD009196 | NFYA |
| AMEX60DD050294 | LOC106568594[nr] |
| AMEX60DD056471 | LOC114789697[nr] |
| AMEX60DDU001028447 | LOC115076916[nr] |
| AMEX60DDU001000337 | LOC106702905[nr] |
| AMEX60DDU001026908 | AMEX60DDU001026908 |
| AMEX60DDU001026241 | AMEX60DDU001026241 |
| AMEX60DD033968 | AB205_0058810[nr]\|PM20D2[hs] |
| AMEX60DD033896 | AMEX60DD033896 |
| AMEX60DD005607 | EOD39_4630[nr] |
| AMEX60DD051689 | NDUFA4 |
| AMEX60DDU001026324 | AMEX60DDU001026324 |
| AMEX60DD004275 | DR999_PMT13176[nr]\|CTSH[hs] |
| AMEX60DDU001008113 | AMEX60DDU001008113 |
| AMEX60DD000186 | LOC114595149[nr] |
| AMEX60DDU001019722 | LOC102461666[nr] |
| AMEX60DD046532 | LOC105092010[nr]\|ZNF585A[hs] |
| AMEX60DD023771 | AMEX60DD023771 |

| | |
|---|---|
| AMEX60DD046986 | D9C73_028514[nr] |
| AMEX60DD025506 | AMEX60DD025506 |
| AMEX60DDU001029188 | AMEX60DDU001029188 |
| AMEX60DD018107 | E1301_TTI015688[nr] |
| AMEX60DD037866 | LOC114595149[nr] |
| AMEX60DDU001029428 | HNRNPA1[nr] |
| AMEX60DDU001002486 | DPX16_9931[nr] |
| AMEX60DDU001031387 | AMEX60DDU001031387 |
| AMEX60DDU001020301 | PGM3[hs] |
| AMEX60DDU001017699 | LOC108784922[nr]\|P40[hs] |
| AMEX60DD047819 | MRPL30 |
| AMEX60DD038722 | ADAMTS16 |
| AMEX60DDU001002306 | AMEX60DDU001002306 |
| AMEX60DD027274 | LOC115476883[nr] |
| AMEX60DD055635 | PPIG |
| AMEX60DDU001003040 | METTL6 |
| AMEX60DD004052 | AMEX60DD004052 |
| AMEX60DDU001013542 | LOC112543511[nr] |
| AMEX60DD051570 | THAP3 |
| AMEX60DD052379 | ATP13A2 |
| AMEX60DDU001006396 | AMEX60DDU001006396 |
| AMEX60DDU001009020 | AMEX60DDU001009020 |
| AMEX60DD041841 | AMEX60DD041841 |
| AMEX60DD051140 | LOC102574572[nr] |
| AMEX60DDU001033165 | LOC101944505[nr] |
| AMEX60DDU001001773 | AMEX60DDU001001773 |
| AMEX60DDU001021987 | AMEX60DDU001021987 |
| AMEX60DDU001041931 | AMEX60DDU001041931 |
| AMEX60DD040363 | UTP23 |
| AMEX60DDU001034984 | DPX16_9931[nr] |
| AMEX60DD031618 | STXBP2 |
| AMEX60DDU001039972 | AMEX60DDU001039972 |
| AMEX60DD024382 | AMEX60DD024382 |
| AMEX60DDU001038369 | AMEX60DDU001038369 |
| AMEX60DD035592 | WDR92 |
| AMEX60DDU001038846 | LOC108697531[nr] |
| AMEX60DDU001007546 | LOC115091217[nr]\|UQCRC1[hs] |
| AMEX60DDU001013285 | AMEX60DDU001013285 |
| AMEX60DDU001015312 | AMEX60DDU001015312 |
| AMEX60DDU001020509 | AMEX60DDU001020509 |
| AMEX60DD053933 | AMEX60DD053933 |
| AMEX60DD013099 | AMEX60DD013099 |
| AMEX60DDU001021913 | AMEX60DDU001021913 |
| AMEX60DDU001019973 | AMEX60DDU001019973 |
| AMEX60DDU001015234 | AMEX60DDU001015234 |

| | |
| --- | --- |
| AMEX60DD033686 | LOC104269353[nr] |
| AMEX60DD056114 | AMEX60DD056114 |
| AMEX60DD025540 | LOC115081174[nr] |
| AMEX60DD018767 | AMEX60DD018767 |
| AMEX60DDU001030313 | LOC114552212[nr] |
| AMEX60DDU001038294 | AMEX60DDU001038294 |
| AMEX60DD031931 | RTBDN[nr] |
| AMEX60DDU001019835 | AMEX60DDU001019835 |
| AMEX60DDU001034044 | AMEX60DDU001034044 |
| AMEX60DDU001025149 | XELAEV_18000259MG[nr] |
| AMEX60DDU001002042 | AMEX60DDU001002042 |
| AMEX60DD049760 | FCHSD2 |
| AMEX60DD008769 | TCP11 |
| AMEX60DDU001004584 | AMEX60DDU001004584 |
| AMEX60DD012821 | AMEX60DD012821 |
| AMEX60DD045607 | YBX1.S[nr]\|RCNSEP1[hs] |
| AMEX60DD047780 | LOC113406200[nr]\|STAG2[hs] |
| AMEX60DDU001000379 | AMEX60DDU001000379 |
| AMEX60DDU001031784 | AMEX60DDU001031784 |
| AMEX60DDU001035820 | LOC114467931[nr] |
| AMEX60DDU001029372 | LOC115081112[nr] |
| AMEX60DDU001041599 | AMEX60DDU001041599 |
| AMEX60DDU001002491 | AMEX60DDU001002491 |
| AMEX60DDU001003859 | AMEX60DDU001003859 |
| AMEX60DD000603 | OGFOD2 |
| AMEX60DDU001015609 | AMEX60DDU001015609 |
| AMEX60DDU001004466 | AMEX60DDU001004466 |
| AMEX60DDU001031313 | KDM5A |
| AMEX60DD032721 | AMEX60DD032721 |
| AMEX60DDU001031701 | AMEX60DDU001031701 |
| AMEX60DDU001020728 | LOC115370421[nr] |
| AMEX60DD000910 | AMEX60DD000910 |
| AMEX60DD040796 | MROH1 |
| AMEX60DDU001041351 | AMEX60DDU001041351 |
| AMEX60DDU001032149 | AMEX60DDU001032149 |
| AMEX60DDU001010687 | LOC115388170[nr] |
| AMEX60DD051529 | CAMK2N1 |
| AMEX60DD030458 | SMDT1[hs] |
| AMEX60DD054461 | DTX2[nr]\|KIAA1528[hs] |
| AMEX60DDU001012891 | AMEX60DDU001012891 |
| AMEX60DDU001019726 | AMEX60DDU001019726 |
| AMEX60DD011188 | CIPC |
| AMEX60DDU001025437 | LOC102461666[nr] |
| AMEX60DD052551 | AMEX60DD052551 |
| AMEX60DDU001026783 | AMEX60DDU001026783 |

| | |
| --- | --- |
| AMEX60DD023090 | LOC115094265[nr]\|ZNF419[hs] |
| AMEX60DDU001029434 | AMEX60DDU001029434 |
| AMEX60DDU001022620 | AMEX60DDU001022620 |
| AMEX60DDU001029306 | AMEX60DDU001029306 |
| AMEX60DDU001008613 | LOC111948367[nr] |
| AMEX60DD030247 | LOC115079681[nr]\|PCDHGA10[hs] |
| AMEX60DD023244 | AMEX60DD023244 |
| AMEX60DD015227 | AMEX60DD015227 |
| AMEX60DDU001040757 | LOC113088630[nr] |
| AMEX60DDU001023295 | AMEX60DDU001023295 |
| AMEX60DD015774 | AMEX60DD015774 |
| AMEX60DD025488 | AMEX60DD025488 |
| AMEX60DDU001019910 | AMEX60DDU001019910 |
| AMEX60DDU001012790 | AMEX60DDU001012790 |
| AMEX60DD010834 | AMEX60DD010834 |
| AMEX60DD022778 | AMEX60DD022778 |
| AMEX60DD023204 | AMEX60DD023204 |
| AMEX60DDU001018061 | AMEX60DDU001018061 |
| AMEX60DD046292 | AMEX60DD046292 |
| AMEX60DDU001031368 | AMEX60DDU001031368 |
| AMEX60DDU001015425 | AMEX60DDU001015425 |
| AMEX60DDU001039514 | HEPACAM[hs] |
| AMEX60DDU001019137 | AMEX60DDU001019137 |
| AMEX60DDU001021538 | AMEX60DDU001021538 |
| AMEX60DDU001023908 | AMEX60DDU001023908 |
| AMEX60DDU001029065 | AMEX60DDU001029065 |
| AMEX60DDU001038205 | AMEX60DDU001038205 |
| AMEX60DD029496 | HOXC10[nr] |
| AMEX60DDU001004791 | AMEX60DDU001004791 |
| AMEX60DD047579 | AMEX60DD047579 |
| AMEX60DD036517 | NFKBIE |
| AMEX60DDU001001431 | AMEX60DDU001001431 |
| AMEX60DD021211 | MAD1L1 |
| AMEX60DDU001031911 | AMEX60DDU001031911 |
| AMEX60DDU001028931 | AMEX60DDU001028931 |
| AMEX60DDU001024104 | AMEX60DDU001024104 |
| AMEX60DD005629 | GPATCH3 |
| AMEX60DDU001041769 | AMEX60DDU001041769 |
| AMEX60DDU001013318 | AMEX60DDU001013318 |
| AMEX60DD017281 | XILR2.L[nr]\|IGSF1[hs] |
| AMEX60DDU001028798 | LOC108705424[nr] |
| AMEX60DDU001001825 | AMEX60DDU001001825 |
| AMEX60DD051625 | FBXL15 |
| AMEX60DD006840 | FAR2[nr]\|FAR1[hs] |
| AMEX60DD011587 | AMEX60DD011587 |

| | |
|---|---|
| AMEX60DD035622 | LLAP_16877[nr]\|LGALSL[hs] |
| AMEX60DDU001041127 | AMEX60DDU001041127 |
| AMEX60DD011156 | HEATR5B |
| AMEX60DDU001014398 | AMEX60DDU001014398 |
| AMEX60DDU001039707 | LOC107983321[nr] |
| AMEX60DD001623 | MFN1 |
| AMEX60DDU001026251 | AMEX60DDU001026251 |
| AMEX60DDU001024977 | AMEX60DDU001024977 |
| AMEX60DD011568 | GEMIN2 |
| AMEX60DD014065 | AMEX60DD014065 |
| AMEX60DD020247 | AMEX60DD020247 |
| AMEX60DD028024 | AMEX60DD028024 |
| AMEX60DD049352 | XPO4 |
| AMEX60DDU001035457 | AMEX60DDU001035457 |
| AMEX60DD001335 | ZMIZ2 |
| AMEX60DD003403 | IQCH |
| AMEX60DDU001030866 | E1301_TTI023775[nr]\|UNKNOWN[hs] |
| AMEX60DD003514 | MEF2A |
| AMEX60DDU001017378 | AMEX60DDU001017378 |
| AMEX60DDU001031770 | AMEX60DDU001031770 |
| AMEX60DDU001031089 | AMEX60DDU001031089 |
| AMEX60DD015956 | LOC115082141[nr] |
| AMEX60DD054018 | LOC110069939[nr]\|ZNF567[hs] |
| AMEX60DD034848 | DR999_PMT07963[nr]\|PEX7[hs] |
| AMEX60DD025274 | ARL2[nr] |
| AMEX60DD015062 | UBAP2L |
| AMEX60DDU001010796 | AMEX60DDU001010796 |
| AMEX60DDU001028692 | AMEX60DDU001028692 |
| AMEX60DDU001019615 | AMEX60DDU001019615 |
| AMEX60DD046016 | PARPI_0020006[nr] |
| AMEX60DDU001023296 | AMEX60DDU001023296 |
| AMEX60DDU001022725 | AMEX60DDU001022725 |
| AMEX60DD033775 | OSTM1 |
| AMEX60DD030320 | AMEX60DD030320 |
| AMEX60DDU001022284 | AMEX60DDU001022284 |
| AMEX60DDU001014008 | AMEX60DDU001014008 |
| AMEX60DDU001018857 | AMEX60DDU001018857 |
| AMEX60DD042327 | AMEX60DD042327 |
| AMEX60DDU001034475 | AMEX60DDU001034475 |
| AMEX60DDU001012736 | LOC112547415[nr] |
| AMEX60DDU001032778 | LOC102361187[nr] |
| AMEX60DDU001030135 | LOC105357518[nr] |
| AMEX60DD046461 | GM13212[nr]\|ZNF84[hs] |
| AMEX60DD040205 | SPAG1[nr] |
| AMEX60DDU001001147 | PARPI_0024526[nr] |

| | |
| --- | --- |
| AMEX60DD031877 | SPC24.L[nr] |
| AMEX60DD000505 | GATC[hs] |
| AMEX60DD044520 | ETNPPL |
| AMEX60DDU001032731 | AMEX60DDU001032731 |
| AMEX60DD048297 | PARPI_0000735[nr] |
| AMEX60DD023504 | AMEX60DD023504 |
| AMEX60DD019980 | LOC100492755[nr] |
| AMEX60DD011314 | CYP46A1.3.L[nr]\|CYP46A1[hs] |
| AMEX60DD004510 | AMEX60DD004510 |
| AMEX60DD051159 | KIF1B[nr]\|KIF1A[hs] |
| AMEX60DD046620 | LOC115462403[nr]\|ZNF569[hs] |
| AMEX60DDU001026488 | AMEX60DDU001026488 |
| AMEX60DD032021 | DNM2 |
| AMEX60DDU001020050 | AMEX60DDU001020050 |
| AMEX60DD004797 | SBF2 |
| AMEX60DDU001008999 | LOC111570753[nr] |
| AMEX60DDU001021395 | AMEX60DDU001021395 |
| AMEX60DD046589 | PRDM9 |
| AMEX60DDU001025721 | AMEX60DDU001025721 |
| AMEX60DD024635 | SPINT2 |
| AMEX60DD050533 | A6R68_11151[nr] |
| AMEX60DDU001024066 | LOC108708129[nr] |
| AMEX60DDU001034724 | AMEX60DDU001034724 |
| AMEX60DDU001031284 | LOC108698892[nr]\|NYNRIN[hs] |
| AMEX60DDU001041596 | LOC116219103[nr] |
| AMEX60DDU001009250 | AMEX60DDU001009250 |
| AMEX60DDU001010929 | UY3_18610[nr] |
| AMEX60DDU001004604 | AMEX60DDU001004604 |
| AMEX60DDU001021590 | LOC115088534[nr]\|HARBI1[hs] |
| AMEX60DD039470 | DR999_PMT04347[nr]\|ROCK1[hs] |
| AMEX60DDU001033878 | AMEX60DDU001033878 |
| AMEX60DD029464 | LOC102944887[nr]\|GTSF1[hs] |
| AMEX60DDU001022827 | AMEX60DDU001022827 |
| AMEX60DD019858 | RNF220 |
| AMEX60DDU001002432 | AMEX60DDU001002432 |
| AMEX60DD018289 | PIGC |
| AMEX60DDU001001030 | ALKBH3[nr] |
| AMEX60DDU001024200 | AMEX60DDU001024200 |
| AMEX60DDU001026920 | AMEX60DDU001026920 |
| AMEX60DDU001004644 | AMEX60DDU001004644 |
| AMEX60DD041247 | LOC107106186[nr] |
| AMEX60DD035276 | AMEX60DD035276 |
| AMEX60DDU001032555 | AMEX60DDU001032555 |
| AMEX60DDU001022829 | LOC112545207[nr] |
| AMEX60DD056459 | LOC115462245[nr]\|ZNF300[hs] |

| | |
| --- | --- |
| AMEX60DDU001007310 | AMEX60DDU001007310 |
| AMEX60DD014109 | AMEX60DD014109 |
| AMEX60DDU001036366 | ROHU_016695[nr]\|HARBI1[hs] |
| AMEX60DDU001022498 | AMEX60DDU001022498 |
| AMEX60DDU001021419 | AMEX60DDU001021419 |
| AMEX60DD037429 | PARPI_0002003[nr] |
| AMEX60DDU001004490 | AMEX60DDU001004490 |
| AMEX60DD015516 | CNOT1 |
| AMEX60DDU001025062 | AMEX60DDU001025062 |
| AMEX60DDU001002926 | AMEX60DDU001002926 |
| AMEX60DD017085 | SPG7 |
| AMEX60DD027955 | STK36 |
| AMEX60DD035771 | AMEX60DD035771 |
| AMEX60DD007131 | CHK1[nr] |
| AMEX60DDU001018243 | AMEX60DDU001018243 |
| AMEX60DDU001022216 | ROHU_019343[nr] |
| AMEX60DD010033 | AMEX60DD010033 |
| AMEX60DDU001009952 | AMEX60DDU001009952 |
| AMEX60DDU001021297 | AMEX60DDU001021297 |
| AMEX60DDU001030770 | AMEX60DDU001030770 |
| AMEX60DDU001012619 | AMEX60DDU001012619 |
| AMEX60DD033508 | N/A |
| AMEX60DD039202 | ZNF236 |
| AMEX60DDU001008801 | E1301_TTI003913[nr] |
| AMEX60DD003668 | CCPG1 |
| AMEX60DDU001027302 | AMEX60DDU001027302 |
| AMEX60DD052086 | AMEX60DD052086 |
| AMEX60DD056803 | LOC114789635[nr] |
| AMEX60DDU001015126 | AMEX60DDU001015126 |
| AMEX60DD049709 | AMEX60DD049709 |
| AMEX60DD045163 | AMEX60DD045163 |
| AMEX60DDU001036454 | AMEX60DDU001036454 |
| AMEX60DDU001032982 | AMEX60DDU001032982 |
| AMEX60DDU001007691 | AMEX60DDU001007691 |
| AMEX60DDU001023098 | AMEX60DDU001023098 |
| AMEX60DD035673 | LOC111606787[nr]\|ENV[hs] |
| AMEX60DD050677 | AMEX60DD050677 |
| AMEX60DDU001010608 | AMEX60DDU001010608 |
| AMEX60DDU001013662 | AMEX60DDU001013662 |
| AMEX60DDU001019121 | LOC115361035[nr] |
| AMEX60DD021246 | AMEX60DD021246 |
| AMEX60DDU001022627 | AMEX60DDU001022627 |
| AMEX60DD040798 | EPR50_G00110450[nr] |
| AMEX60DD004060 | HYKK |
| AMEX60DD044695 | LARP7 |

| | |
|---|---|
| AMEX60DDU001012217 | AMEX60DDU001012217 |
| AMEX60DD009007 | LOC115458934[nr]\|IKBKE[hs] |
| AMEX60DDU001033917 | AMEX60DDU001033917 |
| AMEX60DD005862 | DNALI1.S[nr]\|DNALI1[hs] |
| AMEX60DDU001028629 | AMEX60DDU001028629 |
| AMEX60DD025569 | LOC115463510[nr]\|SSR4[hs] |
| AMEX60DDU001029487 | AMEX60DDU001029487 |
| AMEX60DDU001036575 | AMEX60DDU001036575 |
| AMEX60DDU001025778 | LOC114021760[nr] |
| AMEX60DDU001018080 | AMEX60DDU001018080 |
| AMEX60DD046499 | RTKN |
| AMEX60DD022913 | LOC114789697[nr]\|ZNF658[hs] |
| AMEX60DDU001031165 | AMEX60DDU001031165 |
| AMEX60DDU001023591 | AMEX60DDU001023591 |
| AMEX60DDU001015632 | LOC109200410[nr]\|LOC105373926[hs] |
| AMEX60DD013178 | GPC2[nr]\|GPC6[hs] |
| AMEX60DD051404 | EEF1A1[hs] |
| AMEX60DDU001006701 | AMEX60DDU001006701 |
| AMEX60DDU001039009 | AMEX60DDU001039009 |
| AMEX60DDU001034222 | AMEX60DDU001034222 |
| AMEX60DD034591 | LOC110221255[nr]\|ZNF397[hs] |
| AMEX60DD026263 | AB205_0181970[nr]\|ZNF620[hs] |
| AMEX60DDU001005811 | AMEX60DDU001005811 |
| AMEX60DDU001024925 | LOC105717776[nr]\|ENV[hs] |
| AMEX60DDU001037864 | LOC112547415[nr] |
| AMEX60DD056015 | LOC115459552[nr]\|HTR5A[hs] |
| AMEX60DD001539 | DHRS4L2[hs] |
| AMEX60DD006690 | PLEKHA5 |
| AMEX60DD055265 | ANKRD44 |
| AMEX60DDU001005031 | GGA3 |
| AMEX60DDU001021231 | AMEX60DDU001021231 |
| AMEX60DDU001037549 | LOC101942723[nr] |
| AMEX60DDU001008883 | AMEX60DDU001008883 |
| AMEX60DDU001006509 | LOC112544649[nr] |
| AMEX60DD019849 | LOC107298083[nr] |
| AMEX60DD024986 | LOC107298083[nr] |
| AMEX60DD015805 | LOC115474281[nr]\|ZNF530[hs] |
| AMEX60DD047826 | TXNDC9 |
| AMEX60DD001608 | AMEX60DD001608 |
| AMEX60DD016877 | LOC113052382[nr] |
| AMEX60DD022167 | MINDY3 |
| AMEX60DDU001030647 | LOC109110470[nr] |
| AMEX60DDU001002607 | LOC109110470[nr] |
| AMEX60DD011626 | AMEX60DD011626 |
| AMEX60DD000890 | AMEX60DD000890 |

| | |
| --- | --- |
| AMEX60DD002040 | XRN1 |
| AMEX60DDU001007382 | AMEX60DDU001007382 |
| AMEX60DDU001026230 | AMEX60DDU001026230 |
| AMEX60DD008613 | TNNI1 |
| AMEX60DD052517 | ACTA2 |
| AMEX60DDU001030289 | AMEX60DDU001030289 |
| AMEX60DDU001009167 | AMEX60DDU001009167 |
| AMEX60DD047818 | LOC109920676[nr]\|ABCC5[hs] |
| AMEX60DD009736 | AMEX60DD009736 |
| AMEX60DDU001000832 | AMEX60DDU001000832 |
| AMEX60DDU001006082 | AMEX60DDU001006082 |
| AMEX60DD031546 | AMEX60DD031546 |
| AMEX60DDU001025419 | AMEX60DDU001025419 |
| AMEX60DD016787 | BGLAP |
| AMEX60DDU001002834 | AMEX60DDU001002834 |
| AMEX60DD012472 | LOC114789635[nr]\|ZNF420[hs] |
| AMEX60DDU001026423 | AMEX60DDU001026423 |
| AMEX60DD031503 | DCXR[nr] |
| AMEX60DD043862 | AMEX60DD043862 |
| AMEX60DD054759 | AMEX60DD054759 |
| AMEX60DD011810 | MAP4K5 |
| AMEX60DDU001013065 | AMEX60DDU001013065 |
| AMEX60DD013622 | AMEX60DD013622 |
| AMEX60DD045122 | MAP9 |
| AMEX60DDU001038927 | AMEX60DDU001038927 |
| AMEX60DDU001009056 | PARPI_0004086[nr] |
| AMEX60DD002215 | AMEX60DD002215 |
| AMEX60DDU001017581 | LOC106578354[nr] |
| AMEX60DD032203 | LOC107106186[nr]\|ZNF268[hs] |
| AMEX60DDU001010806 | AMEX60DDU001010806 |
| AMEX60DDU001010658 | LOC114645554[nr] |
| AMEX60DDU001000192 | LOC115080999[nr]\|CPT1A[hs] |
| AMEX60DDU001030867 | AMEX60DDU001030867 |
| AMEX60DD054728 | AMEX60DD054728 |
| AMEX60DD012645 | AMEX60DD012645 |
| AMEX60DD033286 | ASAP2 |
| AMEX60DDU001034768 | AMEX60DDU001034768 |
| AMEX60DDU001012856 | AMEX60DDU001012856 |
| AMEX60DD034744 | AMEX60DD034744 |
| AMEX60DDU001026258 | AMEX60DDU001026258 |
| AMEX60DD021605 | INSIG1 |
| AMEX60DDU001004092 | AMEX60DDU001004092 |
| AMEX60DD046549 | LOC100675731[nr]\|PRDM9[hs] |
| AMEX60DD020177 | LOC107106349[nr]\|ZNF850[hs] |
| AMEX60DD044341 | FOCAD |

| | |
|---|---|
| AMEX60DDU001023856 | AMEX60DDU001023856 |
| AMEX60DDU001016258 | AMEX60DDU001016258 |
| AMEX60DDU001025045 | AMEX60DDU001025045 |
| AMEX60DDU001002875 | AMEX60DDU001002875 |
| AMEX60DDU001033088 | LOC106707053[nr] |
| AMEX60DDU001028299 | AMEX60DDU001028299 |
| AMEX60DDU001029866 | AMEX60DDU001029866 |
| AMEX60DD049536 | CEP57.S[nr]\|CEP57[hs] |
| AMEX60DD056352 | AMEX60DD056352 |
| AMEX60DDU001031842 | LOC114569086[nr] |
| AMEX60DD043329 | LOC115481765[nr]\|GLYATL1B[hs] |
| AMEX60DD053190 | AMEX60DD053190 |
| AMEX60DD050644 | CAMSAP1 |
| AMEX60DD003889 | NPTN |
| AMEX60DDU001030715 | AMEX60DDU001030715 |
| AMEX60DDU001012514 | AMEX60DDU001012514 |
| AMEX60DDU001012715 | AMEX60DDU001012715 |
| AMEX60DD009242 | LOC101884524[nr] |
| AMEX60DD038870 | EXOC3 |
| AMEX60DD008253 | NDUFA12 |
| AMEX60DDU001041768 | AMEX60DDU001041768 |
| AMEX60DD001031 | PLBD2 |
| AMEX60DDU001034927 | LOC111194348[nr] |
| AMEX60DDU001016619 | DPX16_12726[nr] |
| AMEX60DDU001034031 | LOC113406115[nr] |
| AMEX60DDU001010027 | AMEX60DDU001010027 |
| AMEX60DD042294 | LOC101346727[nr]\|CDK7[hs] |
| AMEX60DD024806 | LOC106567817[nr] |
| AMEX60DD017407 | AMEX60DD017407 |
| AMEX60DD042580 | NR2F1 |
| AMEX60DDU001005503 | AMEX60DDU001005503 |
| AMEX60DD024025 | ISY1 |
| AMEX60DD027765 | AMEX60DD027765 |
| AMEX60DDU001007001 | AMEX60DDU001007001 |
| AMEX60DDU001000229 | AMEX60DDU001000229 |
| AMEX60DDU001032572 | LOC340211[hs] |
| AMEX60DD033670 | DR999_PMT03978[nr]\|LCA5[hs] |
| AMEX60DD037205 | AMEX60DD037205 |
| AMEX60DD012949 | ELP5 |
| AMEX60DDU001003087 | AMEX60DDU001003087 |
| AMEX60DD017028 | LOC111944620[nr] |
| AMEX60DDU001011875 | AMEX60DDU001011875 |
| AMEX60DDU001011078 | AMEX60DDU001011078 |
| AMEX60DD032971 | CD2AP |
| AMEX60DDU001002616 | AMEX60DDU001002616 |

| | |
| --- | --- |
| AMEX60DD052546 | D4764_11G0007240[nr] |
| AMEX60DDU001031147 | AMEX60DDU001031147 |
| AMEX60DD056733 | AMEX60DD056733 |
| AMEX60DDU001008230 | AMEX60DDU001008230 |
| AMEX60DDU001012921 | LOC106733090[nr] |
| AMEX60DD035384 | PUS10 |
| AMEX60DDU001026017 | AMEX60DDU001026017 |
| AMEX60DD055991 | SLC35F5 |
| AMEX60DDU001019014 | AMEX60DDU001019014 |
| AMEX60DDU001009059 | AMEX60DDU001009059 |
| AMEX60DD020143 | LOC107106186[nr] |
| AMEX60DDU001036580 | DXO[nr] |
| AMEX60DDU001033153 | AMEX60DDU001033153 |
| AMEX60DDU001018266 | AMEX60DDU001018266 |
| AMEX60DD018585 | PLA2G4A[nr] |
| AMEX60DDU001001685 | ABHD11 |
| AMEX60DDU001006151 | AMEX60DDU001006151 |
| AMEX60DD020170 | AMEX60DD020170 |
| AMEX60DD035760 | M91_14132[nr] |
| AMEX60DD031194 | PRKAR1A |
| AMEX60DD021288 | CTDSPL |
| AMEX60DD010077 | LOC114552212[nr] |
| AMEX60DD046716 | NPM1[nr] |
| AMEX60DDU001020219 | LOC106702273[nr]\|ENV[hs] |
| AMEX60DDU001006748 | LOC113120717[nr] |
| AMEX60DD007760 | AMEX60DD007760 |
| AMEX60DD019117 | AMEX60DD019117 |
| AMEX60DD022939 | LOC114789635[nr] |
| AMEX60DDU001028356 | AMEX60DDU001028356 |
| AMEX60DD050339 | NTMT1 |
| AMEX60DD025364 | GNAO1[nr] |
| AMEX60DDU001028287 | LOC114842160[nr]\|ERV3-2[hs] |
| AMEX60DD044124 | SLC49A3 |
| AMEX60DD007289 | AMEX60DD007289 |
| AMEX60DDU001040006 | AMEX60DDU001040006 |
| AMEX60DDU001022913 | LOC114227192[nr] |
| AMEX60DD005838 | INPP5B |
| AMEX60DDU001027342 | LOC112543511[nr] |
| AMEX60DDU001033343 | AMEX60DDU001033343 |
| AMEX60DDU001029089 | AMEX60DDU001029089 |
| AMEX60DD051693 | HNRNPL[nr] |
| AMEX60DDU001041981 | AMEX60DDU001041981 |
| AMEX60DD008641 | AMEX60DD008641 |
| AMEX60DD001311 | NUDCD3 |
| AMEX60DD052976 | AMEX60DD052976 |

| | |
|---|---|
| AMEX60DD022789 | PLCL2 |
| AMEX60DD028924 | DV515_00006940[nr] |
| AMEX60DD031536 | LOC115094349[nr]\|ZNF282[hs] |
| AMEX60DD023126 | PGRP1[nr]\|PGLYRP1[hs] |
| AMEX60DDU001028885 | LOC107721237[nr] |
| AMEX60DDU001023721 | AMEX60DDU001023721 |
| AMEX60DDU001002550 | LOC102461666[nr] |
| AMEX60DD024240 | APEH |
| AMEX60DD045270 | AMEX60DD045270 |
| AMEX60DDU001033882 | AMEX60DDU001033882 |
| AMEX60DD023172 | BORCS6 |
| AMEX60DD026196 | CYTB |
| AMEX60DDU001021892 | AMEX60DDU001021892 |
| AMEX60DDU001003737 | AMEX60DDU001003737 |
| AMEX60DDU001034094 | AMEX60DDU001034094 |
| AMEX60DD001388 | PCYOX1 |
| AMEX60DDU001013168 | LOC112117576[nr] |
| AMEX60DD021932 | LOC112543511[nr] |
| AMEX60DDU001023609 | AMEX60DDU001023609 |
| AMEX60DD046923 | KPNA1 |
| AMEX60DDU001013591 | AMEX60DDU001013591 |
| AMEX60DD006190 | LOC114595135[nr]\|ZNF850[hs] |
| AMEX60DDU001001223 | AMEX60DDU001001223 |
| AMEX60DDU001034544 | AMEX60DDU001034544 |
| AMEX60DD040549 | NDRG1[hs] |
| AMEX60DDU001040985 | UY3_10192[nr] |
| AMEX60DDU001008676 | EOD39_0181[nr]\|GLYR1[hs] |
| AMEX60DDU001022788 | AMEX60DDU001022788 |
| AMEX60DD021609 | AMEX60DD021609 |
| AMEX60DD034600 | LYST |
| AMEX60DD042888 | DPX16_21124[nr] |
| AMEX60DD025316 | MARK2 |
| AMEX60DD029401 | LOC115094349[nr]\|FLJ20755[hs] |
| AMEX60DDU001038896 | AMEX60DDU001038896 |
| AMEX60DDU001032488 | AMEX60DDU001032488 |
| AMEX60DD023002 | LOC114651675[nr] |
| AMEX60DD013159 | AMEX60DD013159 |
| AMEX60DDU001033558 | AMEX60DDU001033558 |
| AMEX60DD028043 | AMEX60DD028043 |
| AMEX60DDU001003043 | AMEX60DDU001003043 |
| AMEX60DD056337 | LOC102461666[nr] |
| AMEX60DDU001035790 | LOC108718530[nr]\|ERV3-2[hs] |
| AMEX60DDU001015804 | LOC106733090[nr] |
| AMEX60DDU001002559 | AMEX60DDU001002559 |
| AMEX60DD040460 | NDUFB9[nr] |

| | |
|---|---|
| AMEX60DDU001010567 | DPX16_9931[nr] |
| AMEX60DDU001007606 | AMEX60DDU001007606 |
| AMEX60DD015383 | AMEX60DD015383 |
| AMEX60DD020707 | AMEX60DD020707 |
| AMEX60DD020230 | AXIN1 |
| AMEX60DDU001028141 | HNRNPA1[nr] |
| AMEX60DDU001026174 | AMEX60DDU001026174 |
| AMEX60DDU001020416 | LOC113419749[nr] |
| AMEX60DDU001040191 | AMEX60DDU001040191 |
| AMEX60DD013494 | LOC112547415[nr] |
| AMEX60DDU001006357 | D4764_20G0003880[nr] |
| AMEX60DDU001013411 | AMEX60DDU001013411 |
| AMEX60DDU001023290 | AMEX60DDU001023290 |
| AMEX60DD002221 | ING5[nr]\|D2HGDH[hs] |
| AMEX60DDU001008750 | LOC115396492[nr] |
| AMEX60DD007087 | MKRN1 |
| AMEX60DDU001031706 | AMEX60DDU001031706 |
| AMEX60DDU001009157 | LOC107378481[nr] |
| AMEX60DDU001041506 | AMEX60DDU001041506 |
| AMEX60DD000915 | LOC113746826[nr]\|LOC105373926[hs] |
| AMEX60DD002393 | SLC35G2 |
| AMEX60DDU001019341 | AMEX60DDU001019341 |
| AMEX60DD046115 | LOC103048383[nr]\|CHMP3[hs] |
| AMEX60DDU001007364 | COX7B.L[nr]\|COX7B[hs] |
| AMEX60DDU001022807 | LOC115084588[nr] |
| AMEX60DD011704 | LOC103582858[nr] |
| AMEX60DDU001036737 | AMEX60DDU001036737 |
| AMEX60DDU001041772 | AMEX60DDU001041772 |
| AMEX60DD045921 | S100P[nr] |
| AMEX60DD040825 | LOC113150605[nr] |
| AMEX60DD044380 | E1301_TTI003913[nr]\|LOC340211[hs] |
| AMEX60DD020221 | RGS11 |
| AMEX60DD016607 | ITFG1 |
| AMEX60DD011557 | AMEX60DD011557 |
| AMEX60DD011866 | JKAMP |
| AMEX60DD015748 | MPZ |
| AMEX60DDU001030001 | AMEX60DDU001030001 |
| AMEX60DDU001003325 | LOC115370481[nr]\|HARBI1[hs] |
| AMEX60DD017030 | CHTF8 |
| AMEX60DDU001029789 | AMEX60DDU001029789 |
| AMEX60DDU001022454 | AMEX60DDU001022454 |
| AMEX60DDU001007270 | LOC103281815[nr] |
| AMEX60DDU001012000 | LOC102461666[nr] |
| AMEX60DD030239 | LOC115079990[nr]\|PCDHGA12[hs] |
| AMEX60DDU001029696 | AMEX60DDU001029696 |

| | |
|---|---|
| AMEX60DD043845 | DCAF10 |
| AMEX60DD029151 | AMEX60DD029151 |
| AMEX60DD048412 | NFKBIZ |
| AMEX60DDU001028077 | AMEX60DDU001028077 |
| AMEX60DDU001011939 | LOC106098505[nr]\|UNKNOWN[hs] |
| AMEX60DDU001021601 | LOC112547415[nr] |
| AMEX60DDU001021884 | LOC102461666[nr] |
| AMEX60DD003760 | SECISBP2L |
| AMEX60DDU001006564 | AMEX60DDU001006564 |
| AMEX60DDU001021943 | AMEX60DDU001021943 |
| AMEX60DDU001015207 | AMEX60DDU001015207 |
| AMEX60DDU001028651 | AMEX60DDU001028651 |
| AMEX60DDU001011792 | AMEX60DDU001011792 |
| AMEX60DDU001018658 | AMEX60DDU001018658 |
| AMEX60DDU001009326 | AMEX60DDU001009326 |
| AMEX60DDU001011027 | LOC114772546[nr] |
| AMEX60DDU001035745 | AMEX60DDU001035745 |
| AMEX60DDU001025300 | AMEX60DDU001025300 |
| AMEX60DD050250 | LOC114552212[nr] |
| AMEX60DDU001041634 | E1301_TTI005140[nr] |
| AMEX60DDU001009793 | AMEX60DDU001009793 |
| AMEX60DD016623 | LOC104277034[nr]\|C16ORF87[hs] |
| AMEX60DDU001039217 | AMEX60DDU001039217 |
| AMEX60DD017188 | LOC110520022[nr]\|HSBP1[hs] |
| AMEX60DDU001022900 | AMEX60DDU001022900 |
| AMEX60DD002630 | AMEX60DD002630 |
| AMEX60DDU001026428 | LOC115815443[nr] |
| AMEX60DD034597 | AMEX60DD034597 |
| AMEX60DD030986 | AMEX60DD030986 |
| AMEX60DD028131 | LOC101936084[nr]\|URGCP[hs] |
| AMEX60DD023554 | VMD2[nr] |
| AMEX60DD033103 | AMEX60DD033103 |
| AMEX60DDU001036917 | LOC104935452[nr] |
| AMEX60DD010719 | MSH5 |
| AMEX60DDU001016917 | AMEX60DDU001016917 |
| AMEX60DDU001002910 | AMEX60DDU001002910 |
| AMEX60DDU001007060 | AMEX60DDU001007060 |
| AMEX60DDU001041396 | AMEX60DDU001041396 |
| AMEX60DDU001007738 | LOC106705729[nr] |
| AMEX60DD035587 | PPP3R1[nr] |
| AMEX60DDU001017977 | AMEX60DDU001017977 |
| AMEX60DD025164 | TLR5L[nr]\|TLR5[hs] |
| AMEX60DD020755 | LOC115476498[nr] |
| AMEX60DDU001029419 | AMEX60DDU001029419 |
| AMEX60DDU001033290 | AMEX60DDU001033290 |

| | |
| --- | --- |
| AMEX60DDU001036265 | AMEX60DDU001036265 |
| AMEX60DD037784 | AMEX60DD037784 |
| AMEX60DDU001024560 | AMEX60DDU001024560 |
| AMEX60DDU001002155 | DPX16_12726[nr] |
| AMEX60DD007001 | LOC112544605[nr] |
| AMEX60DD025152 | DPP3 |
| AMEX60DD035572 | AMEX60DD035572 |
| AMEX60DD005833 | AMEX60DD005833 |
| AMEX60DDU001029358 | LOC115396500[nr] |
| AMEX60DD004798 | LOC109914739[nr]\|SBF2[hs] |
| AMEX60DDU001035271 | LOC102349617[nr] |
| AMEX60DDU001019234 | AMEX60DDU001019234 |
| AMEX60DD043405 | LOC100336617[nr] |
| AMEX60DDU001009147 | AMEX60DDU001009147 |
| AMEX60DDU001024605 | AMEX60DDU001024605 |
| AMEX60DDU001033119 | AMEX60DDU001033119 |
| AMEX60DD015097 | PRPF3[nr] |
| AMEX60DD052134 | LOC116219103[nr] |
| AMEX60DD048191 | FD754_021723[nr]\|TM9SF2[hs] |
| AMEX60DD028515 | LOC102682666[nr]\|UQCC1[hs] |
| AMEX60DD012541 | AMEX60DD012541 |
| AMEX60DD014397 | AMEX60DD014397 |
| AMEX60DD014681 | AMEX60DD014681 |
| AMEX60DD014794 | AMEX60DD014794 |
| AMEX60DD015456 | AMEX60DD015456 |
| AMEX60DDU001032816 | AMEX60DDU001032816 |
| AMEX60DDU001003047 | UY3_00202[nr] |
| AMEX60DD049857 | ARAP1 |
| AMEX60DDU001033644 | AMEX60DDU001033644 |
| AMEX60DD024591 | PLD3 |
| AMEX60DD035203 | BIRC6 |
| AMEX60DDU001005860 | AMEX60DDU001005860 |
| AMEX60DDU001027251 | AMEX60DDU001027251 |
| AMEX60DD030736 | AMEX60DD030736 |
| AMEX60DD023066 | ZNF432[nr]\|ZNF268[hs] |
| AMEX60DDU001013055 | AMEX60DDU001013055 |
| AMEX60DDU001037987 | AMEX60DDU001037987 |
| AMEX60DDU001019304 | AMEX60DDU001019304 |
| AMEX60DD029285 | KDELR3 |
| AMEX60DD005298 | PACSIN3 |
| AMEX60DDU001014002 | AMEX60DDU001014002 |
| AMEX60DDU001025201 | AMEX60DDU001025201 |
| AMEX60DDU001010260 | LOC105995284[nr]\|LOC105377641[hs] |
| AMEX60DDU001025424 | AMEX60DDU001025424 |
| AMEX60DDU001017890 | AMEX60DDU001017890 |

| | |
|---|---|
| AMEX60DD054492 | SH2B2 |
| AMEX60DDU001017049 | LOC107702178[nr] |
| AMEX60DD010104 | LOC115481450[nr]\|KRT15[hs] |
| AMEX60DD000769 | UBE3B |
| AMEX60DDU001006726 | AMEX60DDU001006726 |
| AMEX60DD033345 | LOC115459133[nr] |
| AMEX60DD008473 | LOC103825860[nr]\|ZNF774[hs] |
| AMEX60DDU001038414 | AMEX60DDU001038414 |
| AMEX60DD026475 | AMEX60DD026475 |
| AMEX60DDU001005059 | AMEX60DDU001005059 |
| AMEX60DD018834 | EXTL2 |
| AMEX60DDU001011046 | AMEX60DDU001011046 |
| AMEX60DDU001024163 | AMEX60DDU001024163 |
| AMEX60DDU001001885 | AMEX60DDU001001885 |
| AMEX60DDU001026707 | AMEX60DDU001026707 |
| AMEX60DDU001000746 | AMEX60DDU001000746 |
| AMEX60DDU001034436 | AMEX60DDU001034436 |
| AMEX60DDU001034797 | AMEX60DDU001034797 |
| AMEX60DDU001004026 | AMEX60DDU001004026 |
| AMEX60DD042227 | SREK1IP1 |
| AMEX60DDU001024936 | LOC112547415[nr] |
| AMEX60DDU001028914 | AMEX60DDU001028914 |
| AMEX60DD025426 | WDR45 |
| AMEX60DDU001024599 | IP6K3[nr] |
| AMEX60DDU001029027 | AMEX60DDU001029027 |
| AMEX60DD007322 | LOC115075390[nr]\|SLC35E4[hs] |
| AMEX60DD018237 | LOC111772992[nr] |
| AMEX60DD031676 | PNPLA6 |
| AMEX60DDU001020792 | AMEX60DDU001020792 |
| AMEX60DD019963 | AMEX60DD019963 |
| AMEX60DD004740 | AMEX60DD004740 |
| AMEX60DD054634 | ALDH3A2[nr]\|ALDH3A1[hs] |
| AMEX60DD000124 | EP400[nr] |
| AMEX60DDU001005784 | AMEX60DDU001005784 |
| AMEX60DD000782 | AMEX60DD000782 |
| AMEX60DD055223 | AMEX60DD055223 |
| AMEX60DD026993 | KCNQ2 |
| AMEX60DDU001024668 | AMEX60DDU001024668 |
| AMEX60DDU001017656 | AMEX60DDU001017656 |
| AMEX60DD013007 | TNFSF12[nr] |
| AMEX60DDU001015179 | AMEX60DDU001015179 |
| AMEX60DDU001005393 | AMEX60DDU001005393 |
| AMEX60DDU001014739 | AMEX60DDU001014739 |
| AMEX60DD051031 | RNF208 |
| AMEX60DD022632 | MTURN |

| | |
|---|---|
| AMEX60DD005871 | C11H1ORF109[nr]\|C1ORF109[hs] |
| AMEX60DD041391 | AMEX60DD041391 |
| AMEX60DDU001009671 | AMEX60DDU001009671 |
| AMEX60DDU001019310 | AMEX60DDU001019310 |
| AMEX60DD031324 | AMEX60DD031324 |
| AMEX60DDU001038871 | AMEX60DDU001038871 |
| AMEX60DDU001023179 | LOC115084588[nr] |
| AMEX60DDU001026752 | AMEX60DDU001026752 |
| AMEX60DD024295 | FBXO27.S[nr]\|FBXO17[hs] |
| AMEX60DD019985 | LOC102356850[nr]\|HORMAD1[hs] |
| AMEX60DDU001003300 | AMEX60DDU001003300 |
| AMEX60DDU001032653 | AMEX60DDU001032653 |
| AMEX60DDU001036647 | AMEX60DDU001036647 |
| AMEX60DDU001028481 | AMEX60DDU001028481 |
| AMEX60DD000151 | TXNRD2[nr] |
| AMEX60DD005611 | MAP3K6[nr]\|MAP3K5[hs] |
| AMEX60DDU001038413 | AMEX60DDU001038413 |
| AMEX60DDU001039435 | LOC102461666[nr] |
| AMEX60DD032596 | EMILIN1[nr] |
| AMEX60DD045777 | LCTL[nr]\|GBA3[hs] |
| AMEX60DDU001005853 | AMEX60DDU001005853 |
| AMEX60DD052253 | AMEX60DD052253 |
| AMEX60DDU001001814 | AMEX60DDU001001814 |
| AMEX60DD005101 | CD44[nr] |
| AMEX60DDU001036308 | AMEX60DDU001036308 |
| AMEX60DD041477 | LOC115092445[nr] |
| AMEX60DDU001012986 | LOC106733090[nr] |
| AMEX60DD014335 | APBA3[nr]\|APBA1[hs] |
| AMEX60DD043729 | MRPL1.S[nr]\|MRPL1[hs] |
| AMEX60DDU001007321 | OLFM2 |
| AMEX60DD011605 | AMEX60DD011605 |
| AMEX60DD009262 | AMEX60DD009262 |
| AMEX60DD055298 | AMEX60DD055298 |
| AMEX60DDU001007761 | AMEX60DDU001007761 |
| AMEX60DDU001007029 | AMEX60DDU001007029 |
| AMEX60DDU001026836 | AMEX60DDU001026836 |
| AMEX60DD005272 | AMEX60DD005272 |
| AMEX60DD002857 | LOC112109005[nr]\|PPP1R3C[hs] |
| AMEX60DD025271 | AMEX60DD025271 |
| AMEX60DD017098 | AMEX60DD017098 |
| AMEX60DDU001007522 | AMEX60DDU001007522 |
| AMEX60DD026239 | LOC115471372[nr] |
| AMEX60DDU001008728 | KLHL12 |
| AMEX60DDU001014573 | AMEX60DDU001014573 |
| AMEX60DDU001039067 | ROHU_028348[nr]\|LC27[hs] |

| | |
|---|---|
| AMEX60DDU001040548 | UY3_00202[nr] |
| AMEX60DD051914 | TBATA |
| AMEX60DD034940 | PRR18 |
| AMEX60DDU001015028 | AMEX60DDU001015028 |
| AMEX60DDU001035773 | AMEX60DDU001035773 |
| AMEX60DDU001023655 | XELAEV_18029152MG[nr] |
| AMEX60DDU001015912 | LOC109069874[nr] |
| AMEX60DDU001007043 | LOC112543511[nr] |
| AMEX60DD033571 | FAM135A |
| AMEX60DDU001038187 | AMEX60DDU001038187 |
| AMEX60DDU001039762 | LOC102351810[nr] |
| AMEX60DD011426 | SYNE3 |
| AMEX60DDU001019105 | AMEX60DDU001019105 |
| AMEX60DDU001007410 | AMEX60DDU001007410 |
| AMEX60DDU001028579 | AMEX60DDU001028579 |
| AMEX60DDU001003116 | LOC110076217[nr] |
| AMEX60DD014720 | TARS3 |
| AMEX60DDU001002857 | DENND6B[nr]\|FLJ12345[hs] |
| AMEX60DD050528 | DNTS_022104[nr]\|PPP6C[hs] |
| AMEX60DD003982 | AMEX60DD003982 |
| AMEX60DD028134 | LOC115094692[nr]\|URGCP[hs] |
| AMEX60DDU001018364 | AMEX60DDU001018364 |
| AMEX60DD014052 | AMEX60DD014052 |
| AMEX60DD013104 | TRAPPC1 |
| AMEX60DD007501 | KIF21A |
| AMEX60DD014385 | LOC115480287[nr]\|UQCR11[hs] |
| AMEX60DDU001025392 | AMEX60DDU001025392 |
| AMEX60DDU001013017 | AMEX60DDU001013017 |
| AMEX60DDU001013387 | AMEX60DDU001013387 |
| AMEX60DDU001000728 | D4764_09G0009520[nr] |
| AMEX60DDU001024628 | AMEX60DDU001024628 |
| AMEX60DDU001020773 | AMEX60DDU001020773 |
| AMEX60DDU001017050 | AMEX60DDU001017050 |
| AMEX60DDU001037871 | AMEX60DDU001037871 |
| AMEX60DD050475 | DR999_PMT14869[nr]\|REXO4[hs] |
| AMEX60DD006864 | ETFBKMT |
| AMEX60DD046711 | LOC110495005[nr] |
| AMEX60DDU001017056 | AMEX60DDU001017056 |
| AMEX60DD049221 | RFC3 |
| AMEX60DD054903 | SMG6[nr] |
| AMEX60DDU001002074 | AMEX60DDU001002074 |
| AMEX60DDU001031339 | AMEX60DDU001031339 |
| AMEX60DDU001012026 | AMEX60DDU001012026 |
| AMEX60DD048192 | AMEX60DD048192 |
| AMEX60DD012879 | POLR2A[nr] |

| | |
| --- | --- |
| AMEX60DDU001000758 | LOC112547415[nr] |
| AMEX60DD054700 | DOC2B |
| AMEX60DD015536 | IL34[nr] |
| AMEX60DDU001037147 | AMEX60DDU001037147 |
| AMEX60DDU001000774 | AMEX60DDU001000774 |
| AMEX60DDU001020780 | AMEX60DDU001020780 |
| AMEX60DDU001020043 | AMEX60DDU001020043 |
| AMEX60DDU001038510 | ROHU_018214[nr] |
| AMEX60DDU001009303 | AMEX60DDU001009303 |
| AMEX60DD025898 | AMEX60DD025898 |
| AMEX60DD051452 | AMEX60DD051452 |
| AMEX60DD004507 | AMEX60DD004507 |
| AMEX60DD025291 | FLRT1 |
| AMEX60DD055070 | CCNYL1 |
| AMEX60DD013324 | ALOXE3 |
| AMEX60DDU001006472 | AMEX60DDU001006472 |
| AMEX60DD002813 | AMEX60DD002813 |
| AMEX60DDU001014242 | LOC109285069[nr]\|KLRF1[hs] |
| AMEX60DD020531 | TMIE |
| AMEX60DD001758 | AMEX60DD001758 |
| AMEX60DDU001004515 | DHX36.S[nr] |
| AMEX60DD050304 | ZER1 |
| AMEX60DDU001017662 | AMEX60DDU001017662 |
| AMEX60DD056711 | LOC114789635[nr]\|ZNF570[hs] |
| AMEX60DD024710 | TMEM160 |
| AMEX60DDU001030410 | LOC112544000[nr] |
| AMEX60DDU001006878 | LOC111559199[nr] |
| AMEX60DDU001020322 | AMEX60DDU001020322 |
| AMEX60DD006164 | MFSD2A |
| AMEX60DD053229 | RAB11FIP2 |
| AMEX60DD049349 | AMEX60DD049349 |
| AMEX60DDU001016761 | AMEX60DDU001016761 |
| AMEX60DDU001001347 | AMEX60DDU001001347 |
| AMEX60DD015293 | RPS17 |
| AMEX60DDU001032205 | DR999_PMT12060[nr]\|LC27[hs] |
| AMEX60DD027618 | GDAP1L1 |
| AMEX60DD012523 | AMEX60DD012523 |
| AMEX60DD036457 | ZNF318[nr] |
| AMEX60DD040472 | AMEX60DD040472 |
| AMEX60DDU001004196 | ROHU_010521[nr] |
| AMEX60DDU001022529 | AMEX60DDU001022529 |
| AMEX60DDU001026181 | AMEX60DDU001026181 |
| AMEX60DDU001014728 | AMEX60DDU001014728 |
| AMEX60DD031363 | RNF213[nr] |
| AMEX60DD034916 | AMEX60DD034916 |

| | |
|---|---|
| AMEX60DD042669 | AMEX60DD042669 |
| AMEX60DDU001035488 | LOC111947635[nr] |
| AMEX60DD014726 | N/A |
| AMEX60DDU001022841 | LOC112547415[nr] |
| AMEX60DDU001008291 | LOC115096411[nr] |
| AMEX60DDU001006649 | LOC108698892[nr]\|NYNRIN[hs] |
| AMEX60DDU001014395 | LOC106705746[nr] |
| AMEX60DDU001021136 | LOC106592987[nr] |
| AMEX60DD042989 | SPIN1 |
| AMEX60DDU001002587 | AMEX60DDU001002587 |
| AMEX60DD020339 | NME4[nr] |
| AMEX60DD053271 | LOC115096038[nr]\|INPP5F[hs] |
| AMEX60DDU001027559 | AMEX60DDU001027559 |
| AMEX60DDU001001182 | LOC115815443[nr]\|PEG10[hs] |
| AMEX60DDU001015851 | AMEX60DDU001015851 |
| AMEX60DDU001038242 | AMEX60DDU001038242 |
| AMEX60DD049738 | AMEX60DD049738 |
| AMEX60DD056158 | AMEX60DD056158 |
| AMEX60DDU001006265 | AMEX60DDU001006265 |
| AMEX60DDU001003986 | AMEX60DDU001003986 |
| AMEX60DD045677 | LOC115461470[nr]\|TLR1[hs] |
| AMEX60DDU001027940 | LOC112547415[nr] |
| AMEX60DDU001000750 | AMEX60DDU001000750 |
| AMEX60DD044653 | LOC115478329[nr] |
| AMEX60DDU001033478 | LOC115083494[nr]\|HARBI1[hs] |
| AMEX60DDU001016898 | LOC115084588[nr] |
| AMEX60DDU001041926 | AMEX60DDU001041926 |
| AMEX60DDU001022452 | AMEX60DDU001022452 |
| AMEX60DDU001003819 | AMEX60DDU001003819 |
| AMEX60DD046555 | PRDM9 |
| AMEX60DD054791 | TRARG1 |
| AMEX60DD027695 | SH3PXD2B |
| AMEX60DDU001021346 | AMEX60DDU001021346 |
| AMEX60DD005357 | AMEX60DD005357 |
| AMEX60DD013895 | LOC116224987[nr] |
| AMEX60DD000334 | AIMP1 |
| AMEX60DDU001019740 | AMEX60DDU001019740 |
| AMEX60DDU001035710 | AMEX60DDU001035710 |
| AMEX60DDU001019318 | AMEX60DDU001019318 |
| AMEX60DD002618 | EFHD1 |
| AMEX60DD047014 | AMEX60DD047014 |
| AMEX60DD022178 | AMEX60DD022178 |
| AMEX60DDU001031036 | PEG10 |
| AMEX60DDU001040496 | HNRNPA1[nr] |
| AMEX60DD033763 | AMEX60DD033763 |

| | |
|---|---|
| AMEX60DD012850 | AMEX60DD012850 |
| AMEX60DD022767 | KAT2B |
| AMEX60DD042731 | AMEX60DD042731 |
| AMEX60DD009905 | AMEX60DD009905 |
| AMEX60DDU001041217 | AMEX60DDU001041217 |
| AMEX60DDU001020235 | AMEX60DDU001020235 |
| AMEX60DD029302 | SOX10 |
| AMEX60DDU001041334 | AMEX60DDU001041334 |
| AMEX60DD051354 | TTC34[nr]\|MMEL1[hs] |
| AMEX60DDU001029223 | AMEX60DDU001029223 |
| AMEX60DDU001034987 | LOC102450277[nr] |
| AMEX60DD036468 | AMEX60DD036468 |
| AMEX60DD002014 | FBXO36 |
| AMEX60DDU001009155 | AMEX60DDU001009155 |
| AMEX60DDU001041540 | AMEX60DDU001041540 |
| AMEX60DDU001001699 | AMEX60DDU001001699 |
| AMEX60DD039546 | AMEX60DD039546 |
| AMEX60DD022454 | SYF2 |
| AMEX60DDU001024417 | IP6K3[nr] |
| AMEX60DDU001014316 | AMEX60DDU001014316 |
| AMEX60DDU001028867 | LOC106523072[nr] |
| AMEX60DDU001024505 | AMEX60DDU001024505 |
| AMEX60DDU001006207 | AMEX60DDU001006207 |
| AMEX60DDU001006858 | AMEX60DDU001006858 |
| AMEX60DDU001035029 | AMEX60DDU001035029 |
| AMEX60DDU001006799 | AMEX60DDU001006799 |
| AMEX60DD023306 | AMEX60DD023306 |
| AMEX60DD043652 | MFHAS1 |
| AMEX60DDU001040315 | LOC103278924[nr]\|RTL1[hs] |
| AMEX60DD041048 | AMEX60DD041048 |
| AMEX60DD003490 | LOC108702766[nr]\|ROMO1[hs] |
| AMEX60DD009833 | LOC114595149[nr] |
| AMEX60DD003528 | LOC103304788[nr]\|LRRK1[hs] |
| AMEX60DD053576 | NFRKB |
| AMEX60DDU001010803 | AMEX60DDU001010803 |
| AMEX60DDU001033381 | AMEX60DDU001033381 |
| AMEX60DD002271 | AMEX60DD002271 |
| AMEX60DD000647 | ANAPC5[nr] |
| AMEX60DDU001022690 | AMEX60DDU001022690 |
| AMEX60DD018242 | AMEX60DD018242 |
| AMEX60DDU001033857 | AMEX60DDU001033857 |
| AMEX60DDU001026195 | LOC114455105[nr] |
| AMEX60DD018176 | RNF2 |
| AMEX60DDU001012073 | AMEX60DDU001012073 |
| AMEX60DD027943 | AMEX60DD027943 |

| | |
| --- | --- |
| AMEX60DDU001024124 | AMEX60DDU001024124 |
| AMEX60DD034063 | SEC63 |
| AMEX60DDU001012116 | AMEX60DDU001012116 |
| AMEX60DDU001001434 | AMEX60DDU001001434 |
| AMEX60DDU001002093 | AMEX60DDU001002093 |
| AMEX60DDU001038591 | AMEX60DDU001038591 |
| AMEX60DDU001013213 | AMEX60DDU001013213 |
| AMEX60DD029910 | NABP2 |
| AMEX60DD020382 | LOC113746826[nr] |
| AMEX60DD021640 | DNAJB6[nr] |
| AMEX60DD055399 | IKZF2 |
| AMEX60DD006066 | AMEX60DD006066 |
| AMEX60DD024061 | TWF2 |
| AMEX60DD011934 | AMEX60DD011934 |
| AMEX60DD051345 | PANK4 |
| AMEX60DD045758 | LOC116043362[nr]\|LC27[hs] |
| AMEX60DDU001008638 | LOC104376251[nr]\|CDH5[hs] |
| AMEX60DDU001024024 | AMEX60DDU001024024 |
| AMEX60DDU001028893 | BBIP1[nr] |
| AMEX60DD017362 | AMEX60DD017362 |
| AMEX60DDU001004853 | AMEX60DDU001004853 |
| AMEX60DD029733 | LLAP_8784[nr]\|LRP1[hs] |
| AMEX60DDU001008184 | LLAP_14715[nr]\|DOT1L[hs] |
| AMEX60DD033675 | NFIA |
| AMEX60DD043604 | AMEX60DD043604 |
| AMEX60DDU001031506 | AMEX60DDU001031506 |
| AMEX60DDU001001813 | CCDC57[nr] |
| AMEX60DDU001021359 | AMEX60DDU001021359 |
| AMEX60DDU001022760 | AMEX60DDU001022760 |
| AMEX60DDU001015861 | AMEX60DDU001015861 |
| AMEX60DD011992 | MIS18BP1 |
| AMEX60DDU001015724 | LOC115472662[nr]\|HARBI1[hs] |
| AMEX60DD004427 | AMEX60DD004427 |
| AMEX60DDU001038103 | AMEX60DDU001038103 |
| AMEX60DDU001001743 | AMEX60DDU001001743 |
| AMEX60DDU001026656 | AMEX60DDU001026656 |
| AMEX60DDU001007371 | AMEX60DDU001007371 |
| AMEX60DD007424 | MPG[nr] |
| AMEX60DDU001008301 | AMEX60DDU001008301 |
| AMEX60DD007022 | PTN[nr] |
| AMEX60DDU001034466 | AMEX60DDU001034466 |
| AMEX60DDU001037447 | LOC112844208[nr] |
| AMEX60DDU001010040 | AMEX60DDU001010040 |
| AMEX60DDU001013629 | LOC115090287[nr] |
| AMEX60DD024221 | UBA1[nr] |

| | |
|---|---|
| AMEX60DDU001026240 | IP6K3[nr] |
| AMEX60DD016504 | AB205_0026660[nr]\|GSG1L2[hs] |
| AMEX60DD054798 | EOD39_19681[nr]\|CPD[hs] |
| AMEX60DD053758 | LOC102460660[nr]\|NBAS[hs] |
| AMEX60DDU001031712 | AMEX60DDU001031712 |
| AMEX60DD051998 | OGDHL |
| AMEX60DDU001036527 | AMEX60DDU001036527 |
| AMEX60DDU001036215 | LOC115084588[nr] |
| AMEX60DDU001023128 | AMEX60DDU001023128 |
| AMEX60DD026171 | ABCB8[nr] |
| AMEX60DDU001026001 | PARPI_0025686[nr] |
| AMEX60DD053900 | LOC115481806[nr]\|TMPRSS4[hs] |
| AMEX60DDU001038663 | LOC108710362[nr] |
| AMEX60DDU001020784 | AMEX60DDU001020784 |
| AMEX60DDU001019175 | AMEX60DDU001019175 |
| AMEX60DD011836 | TMX1 |
| AMEX60DDU001015244 | LOC112547415[nr] |
| AMEX60DD031621 | CAMSAP3[nr]\|CAMSAP2[hs] |
| AMEX60DDU001013002 | AMEX60DDU001013002 |
| AMEX60DD031636 | NOTCH3[nr]\|NOTCH2[hs] |
| AMEX60DDU001010725 | LOC107983669[nr] |
| AMEX60DD012589 | SPEN[nr] |
| AMEX60DDU001028244 | AMEX60DDU001028244 |
| AMEX60DD026119 | ROHU_019343[nr]\|ENV[hs] |
| AMEX60DD047914 | ZNF654 |
| AMEX60DDU001037245 | AMEX60DDU001037245 |
| AMEX60DD032610 | AMEX60DD032610 |
| AMEX60DD004614 | PPP1R32 |
| AMEX60DDU001008461 | AMEX60DDU001008461 |
| AMEX60DD002589 | AMEX60DD002589 |
| AMEX60DDU001005302 | LOC116219103[nr] |
| AMEX60DD053633 | SRPRA |
| AMEX60DDU001038075 | AMEX60DDU001038075 |
| AMEX60DD053514 | THYN1 |
| AMEX60DD023069 | AMEX60DD023069 |
| AMEX60DD004772 | AMEX60DD004772 |
| AMEX60DD004077 | HERC1 |
| AMEX60DDU001034443 | AMEX60DDU001034443 |
| AMEX60DDU001037397 | LOC115134277[nr]\|LOC105373926[hs] |
| AMEX60DD053817 | AMEX60DD053817 |
| AMEX60DDU001015357 | AMEX60DDU001015357 |
| AMEX60DDU001023527 | AMEX60DDU001023527 |
| AMEX60DD022570 | LOC114227282[nr]\|ACAD11[hs] |
| AMEX60DDU001039953 | AMEX60DDU001039953 |
| AMEX60DD035624 | LOC100491791[nr] |

| | |
|---|---|
| AMEX60DD045190 | LOC113837993[nr] |
| AMEX60DD021221 | AMEX60DD021221 |
| AMEX60DD048611 | AMEX60DD048611 |
| AMEX60DD056100 | D9C73_028119[nr] |
| AMEX60DDU001001267 | AMEX60DDU001001267 |
| AMEX60DDU001031933 | AMEX60DDU001031933 |
| AMEX60DD025712 | MGC115312[nr]\|HARBI1[hs] |
| AMEX60DD012559 | LOC114595149[nr] |
| AMEX60DDU001015325 | AMEX60DDU001015325 |
| AMEX60DDU001023576 | AMEX60DDU001023576 |
| AMEX60DDU001032417 | UY3_00202[nr] |
| AMEX60DD051076 | LOC102346284[nr] |
| AMEX60DD003342 | PRC1 |
| AMEX60DD047633 | AMEX60DD047633 |
| AMEX60DDU001016201 | AMEX60DDU001016201 |
| AMEX60DD036345 | DAAM2 |
| AMEX60DD024927 | CDC42BPG[nr]\|CDC42BPA[hs] |
| AMEX60DD045018 | PRMT9 |
| AMEX60DDU001027193 | AMEX60DDU001027193 |
| AMEX60DDU001017869 | IP6K3[nr] |
| AMEX60DD009710 | KANSL1 |
| AMEX60DDU001006835 | AMEX60DDU001006835 |
| AMEX60DD029618 | HIGD1C |
| AMEX60DDU001026410 | GSONMT00003642001[nr] |
| AMEX60DDU001035052 | AMEX60DDU001035052 |
| AMEX60DD001693 | PIGZ |
| AMEX60DDU001010281 | HS2ST1 |
| AMEX60DD017697 | LOC106702273[nr]\|LOC105377641[hs] |
| AMEX60DDU001040217 | AMEX60DDU001040217 |
| AMEX60DD017660 | AMEX60DD017660 |
| AMEX60DD051849 | LOC115095397[nr]\|PRSS12[hs] |
| AMEX60DD056516 | LOC105529008[nr]\|ZNF250[hs] |
| AMEX60DDU001009762 | LOC115422500[nr]\|HARBI1[hs] |
| AMEX60DDU001022980 | AMEX60DDU001022980 |
| AMEX60DDU001032991 | LOC104328429[nr]\|FBXW7[hs] |
| AMEX60DDU001032327 | AMEX60DDU001032327 |
| AMEX60DD037250 | AB205_0123170[nr]\|SLC25A43[hs] |
| AMEX60DD042523 | N/A |
| AMEX60DD009057 | DSTYK |
| AMEX60DD001808 | LOC115438963[nr] |
| AMEX60DD043596 | PRAG1 |
| AMEX60DDU001006686 | AMEX60DDU001006686 |
| AMEX60DD048840 | KLF5 |
| AMEX60DDU001007796 | AMEX60DDU001007796 |
| AMEX60DD019362 | AMEX60DD019362 |

| | |
| --- | --- |
| AMEX60DD043980 | UBA6 |
| AMEX60DD022951 | LOC112106968[nr]\|ZNF79[hs] |
| AMEX60DDU001036262 | AMEX60DDU001036262 |
| AMEX60DDU001012010 | AMEX60DDU001012010 |
| AMEX60DDU001020783 | AMEX60DDU001020783 |
| AMEX60DDU001026979 | AMEX60DDU001026979 |
| AMEX60DDU001022927 | AMEX60DDU001022927 |
| AMEX60DD029835 | FAIM2 |
| AMEX60DDU001035754 | AMEX60DDU001035754 |
| AMEX60DDU001024928 | AMEX60DDU001024928 |
| AMEX60DDU001020482 | AMEX60DDU001020482 |
| AMEX60DD045315 | WDR17[hs] |
| AMEX60DDU001005189 | LOC111973069[nr]\|LOC105373926[hs] |
| AMEX60DD033842 | USP45 |
| AMEX60DDU001028063 | AMEX60DDU001028063 |
| AMEX60DDU001005102 | AMEX60DDU001005102 |
| AMEX60DD003231 | LOC104277210[nr]\|ATP13A5[hs] |
| AMEX60DD053533 | LOC107112316[nr]\|NTM[hs] |
| AMEX60DD053990 | LOC115481971[nr]\|NXPE2[hs] |
| AMEX60DDU001007435 | AMEX60DDU001007435 |
| AMEX60DD031507 | AMEX60DD031507 |
| AMEX60DDU001008667 | LOC112545658[nr] |
| AMEX60DD056170 | CNTNAP5 |
| AMEX60DDU001035315 | AMEX60DDU001035315 |
| AMEX60DDU001027792 | AMEX60DDU001027792 |
| AMEX60DDU001034861 | AMEX60DDU001034861 |
| AMEX60DDU001022766 | AMEX60DDU001022766 |
| AMEX60DDU001010685 | AMEX60DDU001010685 |
| AMEX60DD010801 | AMEX60DD010801 |
| AMEX60DDU001028030 | AMEX60DDU001028030 |
| AMEX60DDU001012136 | LOC114842160[nr]\|ERV3-2[hs] |
| AMEX60DD026782 | AMEX60DD026782 |
| AMEX60DD029453 | AMEX60DD029453 |
| AMEX60DDU001004383 | AMEX60DDU001004383 |
| AMEX60DDU001019501 | LOC106527161[nr] |
| AMEX60DD014958 | AMEX60DD014958 |
| AMEX60DD013998 | DDX49 |
| AMEX60DD035067 | PYGB |
| AMEX60DD043353 | AMEX60DD043353 |
| AMEX60DDU001002439 | AMEX60DDU001002439 |
| AMEX60DDU001007385 | AMEX60DDU001007385 |
| AMEX60DDU001011116 | AMEX60DDU001011116 |
| AMEX60DDU001012644 | AMEX60DDU001012644 |
| AMEX60DD046009 | LLAP_7784[nr] |
| AMEX60DDU001033709 | AMEX60DDU001033709 |

| | |
| --- | --- |
| AMEX60DDU001017911 | PARPI_0010532[nr] |
| AMEX60DD006233 | AMEX60DD006233 |
| AMEX60DDU001004695 | AMEX60DDU001004695 |
| AMEX60DD043278 | TLE1 |
| AMEX60DD046144 | RPIA |
| AMEX60DDU001037284 | AMEX60DDU001037284 |
| AMEX60DD005241 | AMEX60DD005241 |
| AMEX60DDU001040001 | AMEX60DDU001040001 |
| AMEX60DDU001041446 | AMEX60DDU001041446 |
| AMEX60DD030904 | GGA3 |
| AMEX60DDU001038622 | LOC104341351[nr]\|KYAT3[hs] |
| AMEX60DDU001032164 | AMEX60DDU001032164 |
| AMEX60DD046635 | LOC100618583[nr]\|ZNF850[hs] |
| AMEX60DD013177 | STAG3 |
| AMEX60DD011720 | KLHDC2 |
| AMEX60DD014901 | PMVK[nr] |
| AMEX60DDU001018867 | AMEX60DDU001018867 |
| AMEX60DD001531 | POLR2H |
| AMEX60DDU001020770 | AMEX60DDU001020770 |
| AMEX60DDU001027008 | AMEX60DDU001027008 |
| AMEX60DDU001024818 | AMEX60DDU001024818 |
| AMEX60DDU001033934 | AMEX60DDU001033934 |
| AMEX60DD043083 | RCL1 |
| AMEX60DD022988 | AMEX60DD022988 |
| AMEX60DD046678 | AMEX60DD046678 |
| AMEX60DDU001034461 | AMEX60DDU001034461 |
| AMEX60DDU001036772 | AMEX60DDU001036772 |
| AMEX60DDU001038977 | AMEX60DDU001038977 |
| AMEX60DD028995 | SPOCK1 |
| AMEX60DDU001016593 | DPX16_9931[nr] |
| AMEX60DDU001016966 | AMEX60DDU001016966 |
| AMEX60DD037987 | AMEX60DD037987 |
| AMEX60DDU001041144 | AMEX60DDU001041144 |
| AMEX60DDU001007388 | AMEX60DDU001007388 |
| AMEX60DDU001009921 | AMEX60DDU001009921 |
| AMEX60DDU001026968 | LOC106731856[nr] |
| AMEX60DDU001034733 | AMEX60DDU001034733 |
| AMEX60DDU001005959 | AMEX60DDU001005959 |
| AMEX60DDU001036071 | AMEX60DDU001036071 |
| AMEX60DDU001010763 | AMEX60DDU001010763 |
| AMEX60DDU001019606 | LOC115083494[nr] |
| AMEX60DD040911 | LOC107106349[nr]\|ZNF91[hs] |
| AMEX60DDU001000876 | AMEX60DDU001000876 |
| AMEX60DDU001003092 | AMEX60DDU001003092 |
| AMEX60DD053021 | SH3PXD2A[nr] |

| | |
|---|---|
| AMEX60DDU001012543 | AMEX60DDU001012543 |
| AMEX60DDU001029896 | AMEX60DDU001029896 |
| AMEX60DDU001002832 | PARPI_0026573[nr] |
| AMEX60DD032270 | LOC107604614[nr] |
| AMEX60DDU001005944 | AMEX60DDU001005944 |
| AMEX60DDU001017491 | AMEX60DDU001017491 |
| AMEX60DDU001021386 | PARPI_0029192[nr] |
| AMEX60DDU001001399 | AMEX60DDU001001399 |
| AMEX60DD001628 | ACTL6A |
| AMEX60DDU001022029 | AMEX60DDU001022029 |
| AMEX60DD011250 | FLRT2 |
| AMEX60DDU001035506 | AMEX60DDU001035506 |
| AMEX60DD035702 | AMEX60DD035702 |
| AMEX60DDU001020648 | LOC115395143[nr] |
| AMEX60DDU001006335 | D9C73_027967[nr] |
| AMEX60DD047531 | CHMP2B |
| AMEX60DDU001026789 | AMEX60DDU001026789 |
| AMEX60DDU001035580 | AMEX60DDU001035580 |
| AMEX60DDU001037708 | AMEX60DDU001037708 |
| AMEX60DDU001009730 | AMEX60DDU001009730 |
| AMEX60DD048549 | LOC113406022[nr] |
| AMEX60DDU001026898 | AMEX60DDU001026898 |
| AMEX60DD040859 | LOC114595135[nr]\|ZNF420[hs] |
| AMEX60DDU001014828 | AMEX60DDU001014828 |
| AMEX60DDU001003209 | AMEX60DDU001003209 |
| AMEX60DD049244 | AMEX60DD049244 |
| AMEX60DD002556 | AMEX60DD002556 |
| AMEX60DD025864 | PMS2 |
| AMEX60DDU001007015 | HCG_1642748[hs] |
| AMEX60DDU001022223 | LOC115374818[nr] |
| AMEX60DD000565 | ATP6V0A2 |
| AMEX60DD028269 | STX4 |
| AMEX60DD055355 | LOC102946376[nr]\|SUMO3[hs] |
| AMEX60DDU001017196 | AMEX60DDU001017196 |
| AMEX60DD056681 | ELOC |
| AMEX60DDU001001882 | AMEX60DDU001001882 |
| AMEX60DDU001001430 | AMEX60DDU001001430 |
| AMEX60DDU001009807 | AMEX60DDU001009807 |
| AMEX60DDU001009168 | RTL1[hs] |
| AMEX60DD004820 | AMEX60DD004820 |
| AMEX60DDU001024799 | AMEX60DDU001024799 |
| AMEX60DDU001023514 | AMEX60DDU001023514 |
| AMEX60DDU001001939 | PARPI_0014716[nr] |
| AMEX60DDU001005153 | ROHU_019343[nr]\|ENV[hs] |
| AMEX60DDU001004027 | AMEX60DDU001004027 |

| | |
| --- | --- |
| AMEX60DD054021 | LOC115080640[nr]\|ZNF528[hs] |
| AMEX60DD047615 | AMEX60DD047615 |
| AMEX60DDU001011012 | AMEX60DDU001011012 |
| AMEX60DDU001023970 | AMEX60DDU001023970 |
| AMEX60DDU001018129 | AMEX60DDU001018129 |
| AMEX60DDU001009384 | AMEX60DDU001009384 |
| AMEX60DD032067 | CACNA1A |
| AMEX60DD039018 | ERP44 |
| AMEX60DDU001005765 | ZNF644 |
| AMEX60DDU001026344 | AMEX60DDU001026344 |
| AMEX60DD043539 | HPSE |
| AMEX60DDU001029926 | AMEX60DDU001029926 |
| AMEX60DDU001019298 | AMEX60DDU001019298 |
| AMEX60DD040596 | AMEX60DD040596 |
| AMEX60DDU001025332 | AMEX60DDU001025332 |
| AMEX60DD023969 | OGN |
| AMEX60DDU001036150 | AMEX60DDU001036150 |
| AMEX60DD046839 | AMEX60DD046839 |
| AMEX60DD048493 | CNKSR2 |
| AMEX60DDU001002446 | ROHU_035406[nr] |
| AMEX60DD035322 | AMEX60DD035322 |
| AMEX60DDU001015474 | MMAB[nr] |
| AMEX60DD049867 | SFRPX[nr]\|SFRP2[hs] |
| AMEX60DDU001011665 | AMEX60DDU001011665 |
| AMEX60DDU001034449 | AMEX60DDU001034449 |
| AMEX60DD009251 | LOC112547415[nr]\|PEG10[hs] |
| AMEX60DDU001042018 | AMEX60DDU001042018 |
| AMEX60DDU001014011 | AMEX60DDU001014011 |
| AMEX60DD035028 | AMEX60DD035028 |
| AMEX60DDU001019544 | AMEX60DDU001019544 |
| AMEX60DDU001005924 | LOC112547415[nr] |
| AMEX60DDU001001781 | AMEX60DDU001001781 |
| AMEX60DD013061 | AMEX60DD013061 |
| AMEX60DD006266 | PLXNB2 |
| AMEX60DD048909 | LOC104259037[nr]\|DIAPH3[hs] |
| AMEX60DD020415 | MAPK8IP3[hs] |
| AMEX60DDU001002714 | DPX16_22896[nr] |
| AMEX60DDU001029260 | AMEX60DDU001029260 |
| AMEX60DD033378 | LOC115472519[nr] |
| AMEX60DDU001005466 | E1301_TTI005140[nr] |
| AMEX60DD046604 | ZNF84[nr]\|ZNF268[hs] |
| AMEX60DDU001015951 | AMEX60DDU001015951 |
| AMEX60DDU001005883 | AMEX60DDU001005883 |
| AMEX60DD049339 | MICU2.S[nr]\|MICU2[hs] |
| AMEX60DDU001040307 | AMEX60DDU001040307 |

| | |
| --- | --- |
| AMEX60DD026163 | AB205_0054110[nr] |
| AMEX60DD016452 | XB5913757.L[PROVISIONAL:TMEM11][nr]\|TMEM11[hs] |
| AMEX60DD016452 | XB5913757.L[PROVISIONAL:TMEM11][nr]\|ENO1[hs] |
| AMEX60DD053919 | AMEX60DD053919 |
| AMEX60DD038869 | LOC115084727[nr] |
| AMEX60DDU001012737 | LOC101944505[nr] |
| AMEX60DD024592 | PRX[nr]\|AHNAK[hs] |
| AMEX60DDU001041279 | AMEX60DDU001041279 |
| AMEX60DDU001040294 | LOC112544000[nr] |
| AMEX60DDU001018362 | AMEX60DDU001018362 |
| AMEX60DDU001032979 | AMEX60DDU001032979 |
| AMEX60DD025065 | PCNX3[nr] |
| AMEX60DD004588 | FADS2 |
| AMEX60DDU001002286 | AMEX60DDU001002286 |
| AMEX60DDU001026643 | AMEX60DDU001026643 |
| AMEX60DD019935 | AMEX60DD019935 |
| AMEX60DD044610 | C9ORF72 |
| AMEX60DDU001031981 | AMEX60DDU001031981 |
| AMEX60DD017090 | LOC115470957[nr] |
| AMEX60DDU001022185 | AMEX60DDU001022185 |
| AMEX60DDU001002165 | AMEX60DDU001002165 |
| AMEX60DDU001003496 | AMEX60DDU001003496 |
| AMEX60DD044223 | LOC102353713[nr]\|FAM47E[hs] |
| AMEX60DD051104 | AMEX60DD051104 |
| AMEX60DD054713 | LOC115096750[nr]\|SLC47A1[hs] |
| AMEX60DD056671 | LOC114789697[nr]\|ZNF79[hs] |
| AMEX60DDU001016223 | N/A |
| AMEX60DD009335 | PARPI_0017785[nr]\|MRPL52[hs] |
| AMEX60DDU001004979 | AMEX60DDU001004979 |
| AMEX60DDU001035823 | AMEX60DDU001035823 |
| AMEX60DDU001031577 | AMEX60DDU001031577 |
| AMEX60DDU001013474 | LOC115815443[nr] |
| AMEX60DD007356 | AMEX60DD007356 |
| AMEX60DD042078 | SLTM[nr] |
| AMEX60DDU001041010 | LOC115084588[nr] |
| AMEX60DDU001001543 | LOC114582713[nr]\|ZNF567[hs] |
| AMEX60DDU001019561 | HNRNPA1[nr] |
| AMEX60DDU001019199 | AMEX60DDU001019199 |
| AMEX60DD013978 | AMEX60DD013978 |
| AMEX60DDU001008055 | AMEX60DDU001008055 |
| AMEX60DDU001025196 | VMD2[nr] |
| AMEX60DD003290 | AMEX60DD003290 |
| AMEX60DD044512 | OSTC[nr] |
| AMEX60DDU001002129 | AMEX60DDU001002129 |
| AMEX60DDU001012718 | AMEX60DDU001012718 |

| | |
|---|---|
| AMEX60DDU001038535 | AMEX60DDU001038535 |
| AMEX60DD030880 | AMEX60DD030880 |
| AMEX60DDU001011487 | AMEX60DDU001011487 |
| AMEX60DD036367 | DNAH8 |
| AMEX60DDU001018223 | AMEX60DDU001018223 |
| AMEX60DDU001011165 | AMEX60DDU001011165 |
| AMEX60DDU001030484 | CDC42[hs] |
| AMEX60DD021040 | PCSK1N[nr] |
| AMEX60DDU001039796 | AMEX60DDU001039796 |
| AMEX60DDU001011803 | LOC115075497[nr]\|HARBI1[hs] |
| AMEX60DDU001012284 | AMEX60DDU001012284 |
| AMEX60DDU001033277 | VMD2[nr] |
| AMEX60DD054491 | LOC115094348[nr] |
| AMEX60DD012568 | AMEX60DD012568 |
| AMEX60DDU001009453 | AMEX60DDU001009453 |
| AMEX60DDU001023936 | LOC109063935[nr] |
| AMEX60DDU001029678 | LOC115815316[nr] |
| AMEX60DDU001012486 | AMEX60DDU001012486 |
| AMEX60DD043516 | AMEX60DD043516 |
| AMEX60DD028110 | LOC108701920[nr]\|PRSS27[hs] |
| AMEX60DDU001005113 | AMEX60DDU001005113 |
| AMEX60DD039663 | UBE2V2 |
| AMEX60DD035364 | XPO1 |
| AMEX60DD002402 | PCCB.L[nr]\|PCCB[hs] |
| AMEX60DDU001029240 | AMEX60DDU001029240 |
| AMEX60DDU001013416 | LOC115561610[nr] |
| AMEX60DD025583 | PDZD4 |
| AMEX60DD050422 | SETX |
| AMEX60DDU001025543 | AMEX60DDU001025543 |
| AMEX60DD023992 | SLC6A11 |
| AMEX60DDU001041045 | AMEX60DDU001041045 |
| AMEX60DD031433 | AMEX60DD031433 |
| AMEX60DDU001018099 | AMEX60DDU001018099 |
| AMEX60DD046279 | LOC100544235[nr]\|EXOC6B[hs] |
| AMEX60DD042322 | LOC115462277[nr] |
| AMEX60DDU001015970 | AMEX60DDU001015970 |
| AMEX60DD056144 | AMEX60DD056144 |
| AMEX60DDU001039080 | LOC107289552[nr] |
| AMEX60DD000142 | AMEX60DD000142 |
| AMEX60DD018742 | AMEX60DD018742 |
| AMEX60DDU001029946 | AMEX60DDU001029946 |
| AMEX60DDU001018752 | AMEX60DDU001018752 |
| AMEX60DD056661 | AMEX60DD056661 |
| AMEX60DDU001021773 | AMEX60DDU001021773 |
| AMEX60DDU001008187 | AMEX60DDU001008187 |

| | |
|---|---|
| AMEX60DDU001013140 | LOC104371580[nr]\|NLN[hs] |
| AMEX60DD027642 | LOC108793687[nr]\|KCNK15[hs] |
| AMEX60DDU001007986 | AMEX60DDU001007986 |
| AMEX60DDU001011295 | PARPI_0016641[nr] |
| AMEX60DD033732 | PRSS35 |
| AMEX60DDU001023222 | AMEX60DDU001023222 |
| AMEX60DDU001004549 | LOC102461666[nr] |
| AMEX60DD025968 | AMEX60DD025968 |
| AMEX60DDU001010208 | AB205_0160020[nr]\|ACLY[hs] |
| AMEX60DD017629 | AMEX60DD017629 |
| AMEX60DD027597 | AMEX60DD027597 |
| AMEX60DD027598 | AMEX60DD027598 |
| AMEX60DDU001011315 | AMEX60DDU001011315 |
| AMEX60DD034869 | AMEX60DD034869 |
| AMEX60DDU001009113 | AMEX60DDU001009113 |
| AMEX60DDU001001606 | AMEX60DDU001001606 |
| AMEX60DD034108 | AMEX60DD034108 |
| AMEX60DD016881 | LOC116043362[nr] |
| AMEX60DDU001004920 | AMEX60DDU001004920 |
| AMEX60DD027377 | AMEX60DD027377 |
| AMEX60DD039086 | CTDP1 |
| AMEX60DDU001025197 | AMEX60DDU001025197 |
| AMEX60DDU001040614 | AMEX60DDU001040614 |
| AMEX60DDU001019896 | SACM1L |
| AMEX60DD004374 | LOC115651180[nr]\|MUC5AC[hs] |
| AMEX60DDU001023538 | LOC108793937[nr] |
| AMEX60DD043358 | AMEX60DD043358 |
| AMEX60DDU001016077 | LOC111559200[nr] |
| AMEX60DD048572 | AMEX60DD048572 |
| AMEX60DD007110 | PNLDC1 |
| AMEX60DD041014 | AMEX60DD041014 |
| AMEX60DD043611 | LOC115078800[nr] |
| AMEX60DDU001023422 | LOC108696546[nr] |
| AMEX60DDU001024479 | AMEX60DDU001024479 |
| AMEX60DDU001039500 | LOC115383145[nr] |
| AMEX60DDU001021024 | AMEX60DDU001021024 |
| AMEX60DDU001015586 | AMEX60DDU001015586 |
| AMEX60DD053088 | SMC3.S[nr]\|SMC3[hs] |
| AMEX60DD000840 | LOC109067814[nr]\|GRK3[hs] |
| AMEX60DD014961 | TDRKH |
| AMEX60DDU001003475 | LOC108698892[nr]\|NYNRIN[hs] |
| AMEX60DD053503 | ATP12A.S[nr]\|ATP12A[hs] |
| AMEX60DDU001029998 | AMEX60DDU001029998 |
| AMEX60DDU001020036 | AMEX60DDU001020036 |
| AMEX60DDU001027202 | AMEX60DDU001027202 |

| | |
| --- | --- |
| AMEX60DD027161 | LOC114668437[nr]\|NRSN2[hs] |
| AMEX60DD053089 | AMEX60DD053089 |
| AMEX60DD009208 | LOC111943700[nr] |
| AMEX60DDU001041997 | AMEX60DDU001041997 |
| AMEX60DD010076 | KLHL11 |
| AMEX60DDU001038139 | AMEX60DDU001038139 |
| AMEX60DD010485 | LOC115466181[nr]\|NOTCH1[hs] |
| AMEX60DD046590 | LOC108802514[nr]\|ZNF850[hs] |
| AMEX60DDU001027684 | AMEX60DDU001027684 |
| AMEX60DD052427 | WDFY4 |
| AMEX60DD010766 | LOC105357518[nr] |
| AMEX60DDU001027230 | AMEX60DDU001027230 |
| AMEX60DD021228 | AMEX60DD021228 |
| AMEX60DD054383 | AMEX60DD054383 |
| AMEX60DD027013 | AMEX60DD027013 |
| AMEX60DDU001010044 | AMEX60DDU001010044 |
| AMEX60DDU001028517 | LOC108717559[nr]\|CBX1[hs] |
| AMEX60DDU001000361 | LOC111946802[nr]\|RTL1[hs] |
| AMEX60DD024264 | LOC115080640[nr] |
| AMEX60DD031059 | SUZ12 |
| AMEX60DDU001021818 | AMEX60DDU001021818 |
| AMEX60DDU001009553 | AMEX60DDU001009553 |
| AMEX60DDU001037491 | LOC115579713[nr] |
| AMEX60DD006826 | KLHL42 |
| AMEX60DD006486 | E1301_TTI023775[nr] |
| AMEX60DD010521 | SKIV2L |
| AMEX60DDU001040415 | AMEX60DDU001040415 |
| AMEX60DDU001018870 | AMEX60DDU001018870 |
| AMEX60DDU001019887 | DPX16_12726[nr] |
| AMEX60DD050512 | PBX1[hs] |
| AMEX60DDU001007826 | AMEX60DDU001007826 |
| AMEX60DDU001009439 | OPTN |
| AMEX60DD004472 | LOC107523727[nr]\|BRSK2[hs] |
| AMEX60DDU001010484 | LOC113406115[nr] |
| AMEX60DD044139 | LOC115459114[nr]\|CXCL8[hs] |
| AMEX60DDU001038901 | AMEX60DDU001038901 |
| AMEX60DDU001000735 | AMEX60DDU001000735 |
| AMEX60DDU001013271 | LOC115396492[nr] |
| AMEX60DDU001039434 | LOC102462795[nr] |
| AMEX60DDU001010184 | AMEX60DDU001010184 |
| AMEX60DDU001026795 | D9C73_028283[nr] |
| AMEX60DD047769 | TUBGCP5 |
| AMEX60DDU001020091 | ROHU_016906[nr] |
| AMEX60DDU001018815 | AMEX60DDU001018815 |
| AMEX60DDU001036066 | AMEX60DDU001036066 |

| | |
|---|---|
| AMEX60DD012207 | NPAS1[nr]\|NPAS3[hs] |
| AMEX60DDU001028183 | LOC112545447[nr] |
| AMEX60DD015560 | AMEX60DD015560 |
| AMEX60DD038999 | TGFBR1 |
| AMEX60DD015047 | JTB[nr] |
| AMEX60DDU001002009 | AMEX60DDU001002009 |
| AMEX60DDU001040139 | AMEX60DDU001040139 |
| AMEX60DD016517 | AMEX60DD016517 |
| AMEX60DDU001008199 | LOC102934264[nr] |
| AMEX60DD023389 | MGLL |
| AMEX60DD039401 | LDLRAD4 |
| AMEX60DDU001020377 | AMEX60DDU001020377 |
| AMEX60DD028045 | AMEX60DD028045 |
| AMEX60DDU001013027 | AMEX60DDU001013027 |
| AMEX60DDU001020493 | AMEX60DDU001020493 |
| AMEX60DD003858 | MYO9A |
| AMEX60DDU001017107 | LOC100130764 |
| AMEX60DD029565 | LOC115087651[nr]\|LRRC3[hs] |
| AMEX60DD039848 | AMEX60DD039848 |
| AMEX60DDU001019543 | LOC115090048[nr]\|ACOT2[hs] |
| AMEX60DD010148 | TOP2A[hs] |
| AMEX60DD054607 | LOC108798865[nr] |
| AMEX60DD007718 | AMEX60DD007718 |
| AMEX60DD053366 | CHST15 |
| AMEX60DD050057 | HIBCH |
| AMEX60DD017206 | RPL39[nr]\|RPL39P5[hs] |
| AMEX60DDU001004828 | AMEX60DDU001004828 |
| AMEX60DDU001013949 | AMEX60DDU001013949 |
| AMEX60DD046120 | RMND5A |
| AMEX60DDU001019999 | AMEX60DDU001019999 |
| AMEX60DDU001004626 | RPS20 |
| AMEX60DD042120 | DHX29 |
| AMEX60DD001202 | FAHD2A.L[nr]\|FAHD2A[hs] |
| AMEX60DDU001024610 | AMEX60DDU001024610 |
| AMEX60DD050679 | PMPCA |
| AMEX60DDU001034191 | AMEX60DDU001034191 |
| AMEX60DDU001033945 | AMEX60DDU001033945 |
| AMEX60DDU001007304 | AMEX60DDU001007304 |
| AMEX60DDU001015685 | AMEX60DDU001015685 |
| AMEX60DDU001031259 | DPX16_12726[nr] |
| AMEX60DDU001007168 | UY3_18195[nr] |
| AMEX60DD046046 | TACC3 |
| AMEX60DDU001006011 | LOC101944505[nr] |
| AMEX60DDU001031403 | AMEX60DDU001031403 |
| AMEX60DD055626 | WIPF1 |

| | |
|---|---|
| AMEX60DDU001005729 | LOC112543511[nr] |
| AMEX60DDU001036283 | AMEX60DDU001036283 |
| AMEX60DDU001023490 | LOC111190061[nr] |
| AMEX60DD001514 | LOC115657318[nr]\|MUL1[hs] |
| AMEX60DDU001023189 | AMEX60DDU001023189 |
| AMEX60DD006557 | LDHB |
| AMEX60DD051789 | SUPV3L1 |
| AMEX60DDU001034968 | AMEX60DDU001034968 |
| AMEX60DD040828 | LOC107110674[nr]\|CSNK2A1[hs] |
| AMEX60DDU001015196 | LOC114427641[nr] |
| AMEX60DDU001019618 | AMEX60DDU001019618 |
| AMEX60DD005433 | LOC115479691[nr]\|FABP7[hs] |
| AMEX60DDU001034784 | AMEX60DDU001034784 |
| AMEX60DD047325 | ALCAM |
| AMEX60DDU001027963 | AMEX60DDU001027963 |
| AMEX60DD012008 | LOC101932594[nr]\|PACS2[hs] |
| AMEX60DDU001005194 | LOC102461666[nr] |
| AMEX60DDU001011051 | AMEX60DDU001011051 |
| AMEX60DDU001038760 | LOC115095752[nr] |
| AMEX60DDU001022149 | AMEX60DDU001022149 |
| AMEX60DD003455 | AMEX60DD003455 |
| AMEX60DDU001022918 | AMEX60DDU001022918 |
| AMEX60DD048479 | SMS |
| AMEX60DDU001022348 | AMEX60DDU001022348 |
| AMEX60DD007343 | TNKS1BP1 |
| AMEX60DD034821 | AMEX60DD034821 |
| AMEX60DD041141 | ZNF300[nr]\|ZNF268[hs] |
| AMEX60DD050467 | AMEX60DD050467 |
| AMEX60DD026599 | LOC101952642[nr] |
| AMEX60DDU001015177 | RASAL1[nr] |
| AMEX60DD041094 | LOC102568273[nr]\|GIMAP4[hs] |
| AMEX60DDU001026810 | AMEX60DDU001026810 |
| AMEX60DDU001027197 | AMEX60DDU001027197 |
| AMEX60DDU001041200 | AMEX60DDU001041200 |
| AMEX60DDU001001602 | AMEX60DDU001001602 |
| AMEX60DD052765 | UROS |
| AMEX60DD030188 | AMEX60DD030188 |
| AMEX60DD035422 | AMEX60DD035422 |
| AMEX60DDU001024048 | HGFAC[nr] |
| AMEX60DD019081 | KYAT3 |
| AMEX60DD018915 | AMEX60DD018915 |
| AMEX60DD050238 | AMEX60DD050238 |
| AMEX60DDU001041805 | AMEX60DDU001041805 |
| AMEX60DDU001022636 | AMEX60DDU001022636 |
| AMEX60DD049059 | AMEX60DD049059 |

| | |
|---|---|
| AMEX60DDU001036615 | UY3_18610[nr] |
| AMEX60DDU001010986 | AMEX60DDU001010986 |
| AMEX60DDU001019486 | AMEX60DDU001019486 |
| AMEX60DDU001007031 | AMEX60DDU001007031 |
| AMEX60DD008397 | APPL2 |
| AMEX60DD027516 | AMEX60DD027516 |
| AMEX60DDU001024473 | AMEX60DDU001024473 |
| AMEX60DD015411 | PARPI_0014898[nr] |
| AMEX60DDU001022381 | AMEX60DDU001022381 |
| AMEX60DD007442 | AMEX60DD007442 |
| AMEX60DD022974 | LOC114789697[nr] |
| AMEX60DD010230 | GPR179[nr]\|GPR158[hs] |
| AMEX60DDU001038487 | AMEX60DDU001038487 |
| AMEX60DD046459 | LOC101101875[nr]\|PRDM9[hs] |
| AMEX60DD036478 | XPO5 |
| AMEX60DD021120 | LOC115462398[nr]\|EBP[hs] |
| AMEX60DD019324 | MIER1 |
| AMEX60DD046939 | RABL3 |
| AMEX60DDU001028555 | LOC115076916[nr] |
| AMEX60DD036535 | LOC115086658[nr]\|CUL9[hs] |
| AMEX60DDU001009892 | AMEX60DDU001009892 |
| AMEX60DD004024 | AMEX60DD004024 |
| AMEX60DDU001012721 | PARPI_0017348[nr] |
| AMEX60DDU001020611 | AMEX60DDU001020611 |
| AMEX60DDU001017522 | LOC112543511[nr] |
| AMEX60DDU001000702 | LOC115075634[nr] |
| AMEX60DDU001012475 | TERF1 |
| AMEX60DDU001016011 | AMEX60DDU001016011 |
| AMEX60DD037511 | STK26 |
| AMEX60DDU001025504 | AMEX60DDU001025504 |
| AMEX60DDU001004596 | AMEX60DDU001004596 |
| AMEX60DD012196 | HECTD1 |
| AMEX60DD019621 | BTF3L4[hs] |
| AMEX60DD010478 | LOC105357952[nr] |
| AMEX60DD047429 | NCAM2 |
| AMEX60DD056729 | LOC115080317[nr] |
| AMEX60DD011930 | VPS39 |
| AMEX60DD011165 | AMEX60DD011165 |
| AMEX60DDU001007082 | AMEX60DDU001007082 |
| AMEX60DD002891 | AMEX60DD002891 |
| AMEX60DD008619 | AMEX60DD008619 |
| AMEX60DD051467 | ARHGEF10L |
| AMEX60DD019328 | TCTEX1D1 |
| AMEX60DDU001009309 | AMEX60DDU001009309 |
| AMEX60DDU001020289 | LOC112543511[nr] |

| | |
| --- | --- |
| AMEX60DD026226 | ROHU_012255[nr] |
| AMEX60DDU001035679 | AMEX60DDU001035679 |
| AMEX60DD020925 | UBFD1 |
| AMEX60DD029900 | AMEX60DD029900 |
| AMEX60DD025001 | LOC106706246[nr] |
| AMEX60DD031362 | LOC108785793[nr] |
| AMEX60DDU001034754 | LOC115134013[nr] |
| AMEX60DDU001006399 | E1301_TTI023775[nr] |
| AMEX60DD004993 | AMEX60DD004993 |
| AMEX60DD027462 | PARPI_0009046[nr] |
| AMEX60DDU001028048 | AMEX60DDU001028048 |
| AMEX60DDU001004701 | AMEX60DDU001004701 |
| AMEX60DDU001014569 | AMEX60DDU001014569 |
| AMEX60DDU001038828 | LOC115075634[nr] |
| AMEX60DD004194 | AMEX60DD004194 |
| AMEX60DDU001024583 | AMEX60DDU001024583 |
| AMEX60DD021883 | GPR158 |
| AMEX60DD028063 | D4764_17G0006980[nr] |
| AMEX60DD043307 | VPS13A |
| AMEX60DDU001038728 | AMEX60DDU001038728 |
| AMEX60DDU001005363 | AMEX60DDU001005363 |
| AMEX60DDU001009832 | AMEX60DDU001009832 |
| AMEX60DD054224 | LOC115636311[nr] |
| AMEX60DD043983 | GSONMT00062069001[nr] |
| AMEX60DDU001009799 | AMEX60DDU001009799 |
| AMEX60DD054769 | AMEX60DD054769 |
| AMEX60DDU001017285 | AMEX60DDU001017285 |
| AMEX60DDU001007143 | LOC102452183[nr] |
| AMEX60DD051983 | GLUD1 |
| AMEX60DDU001027888 | AMEX60DDU001027888 |
| AMEX60DDU001029822 | AMEX60DDU001029822 |
| AMEX60DD036084 | AMEX60DD036084 |
| AMEX60DD040347 | AMEX60DD040347 |
| AMEX60DDU001007431 | LOC106098505[nr] |
| AMEX60DD006318 | CAV2 |
| AMEX60DDU001008542 | AMEX60DDU001008542 |
| AMEX60DDU001005123 | AMEX60DDU001005123 |
| AMEX60DDU001030502 | AMEX60DDU001030502 |
| AMEX60DDU001018875 | TESPA1[nr] |
| AMEX60DDU001039900 | AMEX60DDU001039900 |
| AMEX60DD022022 | ULK4 |
| AMEX60DDU001000704 | AMEX60DDU001000704 |
| AMEX60DDU001007318 | AMEX60DDU001007318 |
| AMEX60DDU001020897 | AMEX60DDU001020897 |
| AMEX60DDU001014691 | AMEX60DDU001014691 |

| | |
|---|---|
| AMEX60DDU001013808 | AMEX60DDU001013808 |
| AMEX60DDU001029163 | AMEX60DDU001029163 |
| AMEX60DD044048 | LOC108710927[nr]\|SMARCAD1[hs] |
| AMEX60DD014813 | EOD39_6952[nr] |
| AMEX60DD042924 | EOD39_6952[nr] |
| AMEX60DDU001027804 | AMEX60DDU001027804 |
| AMEX60DDU001016843 | AMEX60DDU001016843 |
| AMEX60DDU001031580 | LOC115381268[nr] |
| AMEX60DDU001000701 | AMEX60DDU001000701 |
| AMEX60DDU001015765 | AMEX60DDU001015765 |
| AMEX60DDU001027040 | LOC115080906[nr] |
| AMEX60DDU001005433 | AMEX60DDU001005433 |
| AMEX60DD038071 | LOC104527235[nr]\|ELMO1[hs] |
| AMEX60DDU001010421 | AMEX60DDU001010421 |
| AMEX60DD049955 | LOC102563883[nr]\|ZNF783[hs] |
| AMEX60DDU001029387 | AMEX60DDU001029387 |
| AMEX60DD020150 | LOC108802514[nr]\|ZNF850[hs] |
| AMEX60DDU001001332 | AMEX60DDU001001332 |
| AMEX60DDU001042091 | ROHU_016906[nr] |
| AMEX60DDU001026298 | LOC115388170[nr] |
| AMEX60DD045749 | ANAPC4 |
| AMEX60DDU001024835 | AMEX60DDU001024835 |
| AMEX60DDU001031718 | AMEX60DDU001031718 |
| AMEX60DDU001022465 | AMEX60DDU001022465 |
| AMEX60DDU001002948 | LOC115151306[nr] |
| AMEX60DD049560 | FUT6.2.L[nr]\|FUT4[hs] |
| AMEX60DDU001004877 | AMEX60DDU001004877 |
| AMEX60DD006371 | PRICKLE1 |
| AMEX60DD015764 | DUSP23 |
| AMEX60DD053481 | LOC115166400[nr]\|LOC107986217[hs] |
| AMEX60DD034710 | H355_003272[nr]\|CENPW[hs] |
| AMEX60DDU001031535 | LOC102356884[nr] |
| AMEX60DDU001032831 | AMEX60DDU001032831 |
| AMEX60DDU001038907 | AMEX60DDU001038907 |
| AMEX60DD034467 | MAP4K3 |
| AMEX60DDU001008032 | LOC112543511[nr] |
| AMEX60DDU001033185 | AMEX60DDU001033185 |
| AMEX60DD050365 | ASS1 |
| AMEX60DD014463 | DOT1L |
| AMEX60DDU001041125 | AMEX60DDU001041125 |
| AMEX60DDU001016202 | AMEX60DDU001016202 |
| AMEX60DD047695 | AMEX60DD047695 |
| AMEX60DDU001032009 | AMEX60DDU001032009 |
| AMEX60DDU001020871 | AMEX60DDU001020871 |
| AMEX60DDU001041153 | AMEX60DDU001041153 |

| | |
|---|---|
| AMEX60DDU001000131 | AMEX60DDU001000131 |
| AMEX60DD040432 | ATAD2 |
| AMEX60DDU001027801 | FKBP7 |
| AMEX60DDU001031216 | LOC115426842[nr] |
| AMEX60DD009194 | LOC115650877[nr] |
| AMEX60DDU001035900 | AMEX60DDU001035900 |
| AMEX60DD005908 | EVA1B |
| AMEX60DD002113 | LOC109974404[nr] |
| AMEX60DDU001011219 | AMEX60DDU001011219 |
| AMEX60DD055038 | LOC104272749[nr] |
| AMEX60DDU001035072 | LOC115426258[nr]\|HARBI1[hs] |
| AMEX60DD036147 | MARK1 |
| AMEX60DDU001035113 | AMEX60DDU001035113 |
| AMEX60DDU001009465 | LOC115552261[nr]\|HARBI1[hs] |
| AMEX60DDU001037619 | AMEX60DDU001037619 |
| AMEX60DDU001022485 | AMEX60DDU001022485 |
| AMEX60DDU001040422 | AMEX60DDU001040422 |
| AMEX60DDU001012587 | LOC102461666[nr] |
| AMEX60DD032185 | LOC101949999[nr]\|TRIM39[hs] |
| AMEX60DD011982 | FAUA[nr]\|FAU[hs] |
| AMEX60DD030507 | MGMT[nr] |
| AMEX60DD004271 | WDR76 |
| AMEX60DDU001003785 | LOC104322613[nr] |
| AMEX60DDU001040479 | AMEX60DDU001040479 |
| AMEX60DDU001034985 | D4764_21G0002310[nr] |
| AMEX60DDU001031094 | AMEX60DDU001031094 |
| AMEX60DDU001030255 | LOC108493232[nr] |
| AMEX60DDU001019989 | AMEX60DDU001019989 |
| AMEX60DD009414 | AMEX60DD009414 |
| AMEX60DD050206 | AMEX60DD050206 |
| AMEX60DDU001026415 | AMEX60DDU001026415 |
| AMEX60DD056394 | LOC102361187[nr] |
| AMEX60DDU001040659 | AMEX60DDU001040659 |
| AMEX60DDU001029454 | LOC114595149[nr] |
| AMEX60DD005905 | AMEX60DD005905 |
| AMEX60DD005373 | DNAJC8 |
| AMEX60DD020343 | AMEX60DD020343 |
| AMEX60DD022175 | AMEX60DD022175 |
| AMEX60DD022282 | AMEX60DD022282 |
| AMEX60DD032702 | AMEX60DD032702 |
| AMEX60DDU001018799 | AMEX60DDU001018799 |
| AMEX60DDU001013753 | LOC108803349[nr] |
| AMEX60DDU001005800 | AMEX60DDU001005800 |
| AMEX60DD049474 | AMEX60DD049474 |
| AMEX60DDU001000028 | AMEX60DDU001000028 |

| | |
|---|---|
| AMEX60DDU001013107 | LOC108717197[nr] |
| AMEX60DDU001031033 | AMEX60DDU001031033 |
| AMEX60DD050881 | AMEX60DD050881 |
| AMEX60DDU001039559 | AMEX60DDU001039559 |
| AMEX60DDU001014654 | AMEX60DDU001014654 |
| AMEX60DDU001034681 | DPX16_23792[nr]\|ENV[hs] |
| AMEX60DDU001005462 | NFATC1 |
| AMEX60DDU001027306 | AMEX60DDU001027306 |
| AMEX60DD040805 | LOC115460442[nr]\|ZNFX1[hs] |
| AMEX60DD002615 | LOC115074071[nr] |
| AMEX60DD008750 | AMEX60DD008750 |
| AMEX60DDU001016269 | AMEX60DDU001016269 |
| AMEX60DDU001025230 | AMEX60DDU001025230 |
| AMEX60DDU001006692 | PARPI_0026573[nr] |
| AMEX60DD011895 | LOC115477628[nr]\|COX16[hs] |
| AMEX60DDU001034651 | LOC102461666[nr] |
| AMEX60DD006023 | AMEX60DD006023 |
| AMEX60DDU001028114 | AMEX60DDU001028114 |
| AMEX60DD000105 | AMEX60DD000105 |
| AMEX60DD000172 | ANKLE2 |
| AMEX60DD018497 | LOC101342692[nr]\|RGS18[hs] |
| AMEX60DD014620 | LOC115078259[nr]\|APCS[hs] |
| AMEX60DD047279 | SON |
| AMEX60DD017975 | LOC114595149[nr] |
| AMEX60DD055432 | LOC112842401[nr]\|ERVI-1[hs] |
| AMEX60DDU001036436 | LOC112547415[nr] |
| AMEX60DD054097 | N/A |
| AMEX60DD020859 | TRAF7 |
| AMEX60DD036012 | AMEX60DD036012 |
| AMEX60DDU001025918 | AMEX60DDU001025918 |
| AMEX60DD042766 | E2I00_002337[nr]\|MCC[hs] |
| AMEX60DDU001029914 | AMEX60DDU001029914 |
| AMEX60DDU001019078 | AMEX60DDU001019078 |
| AMEX60DDU001014238 | LOC113430707[nr] |
| AMEX60DDU001038148 | AMEX60DDU001038148 |
| AMEX60DDU001036902 | AMEX60DDU001036902 |
| AMEX60DDU001031720 | LOC112843268[nr] |
| AMEX60DD028502 | AMEX60DD028502 |
| AMEX60DD056480 | LOC115462245[nr]\|ZNF415[hs] |
| AMEX60DDU001025189 | AMEX60DDU001025189 |
| AMEX60DD045622 | SHISA3 |
| AMEX60DDU001010332 | AMEX60DDU001010332 |
| AMEX60DD030756 | LOC115088534[nr]\|HARBI1[hs] |
| AMEX60DDU001017157 | AMEX60DDU001017157 |
| AMEX60DD018255 | RASAL2 |

| | |
|---|---|
| AMEX60DD005416 | AMEX60DD005416 |
| AMEX60DDU001017744 | LOC107104854[nr] |
| AMEX60DD003530 | LRRK1 |
| AMEX60DDU001026851 | AMEX60DDU001026851 |
| AMEX60DD022806 | ANKRD28 |
| AMEX60DD034552 | LOC115094265[nr]\|ZNF33B[hs] |
| AMEX60DDU001013184 | AMEX60DDU001013184 |
| AMEX60DDU001033975 | AMEX60DDU001033975 |
| AMEX60DD030839 | TEN1[nr] |
| AMEX60DD038943 | LOC115531950[nr] |
| AMEX60DDU001003600 | LOC108698892[nr]\|ERV3-2[hs] |
| AMEX60DD048593 | AMEX60DD048593 |
| AMEX60DD042153 | ANKRD55[nr] |
| AMEX60DDU001024584 | LOC115594719[nr] |
| AMEX60DDU001038498 | AMEX60DDU001038498 |
| AMEX60DD043161 | TRPM3 |
| AMEX60DDU001019659 | AMEX60DDU001019659 |
| AMEX60DDU001003042 | AMEX60DDU001003042 |
| AMEX60DD040083 | AMEX60DD040083 |
| AMEX60DD056536 | LOC114789697[nr]\|ZNF551[hs] |
| AMEX60DDU001008033 | LOC103282875[nr]\|RTL1[hs] |
| AMEX60DD024102 | TEX264 |
| AMEX60DD034238 | SLC18B1 |
| AMEX60DDU001001396 | AMEX60DDU001001396 |
| AMEX60DDU001014635 | AMEX60DDU001014635 |
| AMEX60DDU001040657 | AMEX60DDU001040657 |
| AMEX60DDU001030810 | AMEX60DDU001030810 |
| AMEX60DDU001009150 | AMEX60DDU001009150 |
| AMEX60DDU001016664 | AMEX60DDU001016664 |
| AMEX60DD001326 | PARPI_0010863[nr]\|PGAM1[hs] |
| AMEX60DD051890 | AMEX60DD051890 |
| AMEX60DD036318 | PARPI_0010782[nr] |
| AMEX60DD004922 | KIF3A |
| AMEX60DDU001008932 | AMEX60DDU001008932 |
| AMEX60DD019311 | SERBP1 |
| AMEX60DD015149 | SV2A |
| AMEX60DDU001023719 | AMEX60DDU001023719 |
| AMEX60DDU001026248 | LOC112545447[nr] |
| AMEX60DD047372 | AMEX60DD047372 |
| AMEX60DD025139 | AMEX60DD025139 |
| AMEX60DD044046 | PDLIM5 |
| AMEX60DD026038 | TBRG4 |
| AMEX60DD028030 | LOC115093273[nr]\|CLDN6[hs] |
| AMEX60DDU001030406 | AMEX60DDU001030406 |
| AMEX60DDU001032377 | LOC103278924[nr] |

| | |
| --- | --- |
| AMEX60DDU001003964 | AMEX60DDU001003964 |
| AMEX60DDU001008131 | LOC112543511[nr] |
| AMEX60DDU001035494 | AMEX60DDU001035494 |
| AMEX60DDU001021329 | AMEX60DDU001021329 |
| AMEX60DDU001002545 | LOC102461666[nr] |
| AMEX60DDU001007964 | AMEX60DDU001007964 |
| AMEX60DD022936 | AMEX60DD022936 |
| AMEX60DDU001005446 | LOC115371064[nr] |
| AMEX60DDU001032863 | AMEX60DDU001032863 |
| AMEX60DD007733 | XELAEV_18003999MG[nr] |
| AMEX60DDU001036773 | AMEX60DDU001036773 |
| AMEX60DDU001008560 | AMEX60DDU001008560 |
| AMEX60DDU001038202 | AMEX60DDU001038202 |
| AMEX60DDU001009693 | LOC114020171[nr] |
| AMEX60DD056496 | ZFP982[nr] |
| AMEX60DD055881 | LLAP_18835[nr]\|EPC2[hs] |
| AMEX60DDU001041284 | AMEX60DDU001041284 |
| AMEX60DDU001003433 | AMEX60DDU001003433 |
| AMEX60DDU001015897 | AMEX60DDU001015897 |
| AMEX60DD051377 | WBP2NL[nr]\|WBP2[hs] |
| AMEX60DDU001000862 | AMEX60DDU001000862 |
| AMEX60DDU001034166 | AMEX60DDU001034166 |
| AMEX60DDU001035563 | AMEX60DDU001035563 |
| AMEX60DDU001010777 | LOC106098505[nr] |
| AMEX60DDU001010815 | AMEX60DDU001010815 |
| AMEX60DD004623 | TKFC |
| AMEX60DD033687 | TTK |
| AMEX60DD014269 | AMEX60DD014269 |
| AMEX60DDU001007083 | AMEX60DDU001007083 |
| AMEX60DD056439 | ZNF605[nr]\|ZNF572[hs] |
| AMEX60DDU001030531 | LOC115095888[nr] |
| AMEX60DD047474 | RBM11 |
| AMEX60DDU001005061 | AMEX60DDU001005061 |
| AMEX60DDU001026218 | AMEX60DDU001026218 |
| AMEX60DDU001004134 | LOC115470590[nr] |
| AMEX60DDU001019730 | AMEX60DDU001019730 |
| AMEX60DD037024 | SHISA1.1.L[nr]\|SHISA2[hs] |
| AMEX60DD025492 | LOC115533546[nr] |
| AMEX60DDU001000887 | LOC112547415[nr]\|LYSMD1[hs] |
| AMEX60DDU001022831 | AMEX60DDU001022831 |
| AMEX60DDU001020348 | AMEX60DDU001020348 |
| AMEX60DDU001010827 | AMEX60DDU001010827 |
| AMEX60DD000509 | MSI1A[nr]\|MSI1[hs] |
| AMEX60DD039635 | AMEX60DD039635 |
| AMEX60DD015620 | LOC115095299[nr]\|ZDHHC1[hs] |

| | |
|---|---|
| AMEX60DDU001020689 | AMEX60DDU001020689 |
| AMEX60DD017243 | E1301_TTI021299[nr]\|FUT2[hs] |
| AMEX60DDU001032970 | AMEX60DDU001032970 |
| AMEX60DD012974 | UFSP1 |
| AMEX60DDU001018537 | AMEX60DDU001018537 |
| AMEX60DDU001010060 | AMEX60DDU001010060 |
| AMEX60DDU001008213 | LOC112547415[nr] |
| AMEX60DDU001000339 | AMEX60DDU001000339 |
| AMEX60DD025536 | APEX2 |
| AMEX60DD032393 | AMEX60DD032393 |
| AMEX60DDU001011075 | AMEX60DDU001011075 |
| AMEX60DDU001017546 | LOC112547415[nr] |
| AMEX60DD036143 | RPL37 |
| AMEX60DDU001009914 | AMEX60DDU001009914 |
| AMEX60DD052165 | KAT6B |
| AMEX60DD034365 | BCLAF1 |
| AMEX60DD042608 | RFESD |
| AMEX60DDU001004003 | AMEX60DDU001004003 |
| AMEX60DDU001031943 | PARPI_0007370[nr] |
| AMEX60DD026931 | AMEX60DD026931 |
| AMEX60DD030729 | AMEX60DD030729 |
| AMEX60DD037185 | AMEX60DD037185 |
| AMEX60DDU001027553 | AMEX60DDU001027553 |
| AMEX60DDU001039449 | LOC112844208[nr] |
| AMEX60DD053783 | SC5D |
| AMEX60DDU001035693 | AMEX60DDU001035693 |
| AMEX60DD015884 | AMEX60DD015884 |
| AMEX60DDU001035821 | AMEX60DDU001035821 |
| AMEX60DDU001020774 | AMEX60DDU001020774 |
| AMEX60DDU001031083 | WDR11 |
| AMEX60DDU001025944 | LOC115094109[nr] |
| AMEX60DD025785 | AMEX60DD025785 |
| AMEX60DDU001040687 | LOC115460730[nr] |
| AMEX60DDU001011713 | AMEX60DDU001011713 |
| AMEX60DD032126 | AMEX60DD032126 |
| AMEX60DD014525 | ACER1 |
| AMEX60DD025542 | TREX2 |
| AMEX60DDU001020730 | AMEX60DDU001020730 |
| AMEX60DDU001004936 | AMEX60DDU001004936 |
| AMEX60DDU001021080 | AMEX60DDU001021080 |
| AMEX60DDU001013265 | AMEX60DDU001013265 |
| AMEX60DD038994 | AMEX60DD038994 |
| AMEX60DD022112 | LOC114227192[nr] |
| AMEX60DDU001028883 | AMEX60DDU001028883 |
| AMEX60DD054589 | AMEX60DD054589 |

| | |
| --- | --- |
| AMEX60DDU001010911 | AMEX60DDU001010911 |
| AMEX60DDU001025962 | DPX16_21124[nr] |
| AMEX60DDU001041532 | AMEX60DDU001041532 |
| AMEX60DD041021 | NHLRC3 |
| AMEX60DDU001040336 | AMEX60DDU001040336 |
| AMEX60DDU001029443 | AMEX60DDU001029443 |
| AMEX60DDU001003989 | AMEX60DDU001003989 |
| AMEX60DD035942 | LOC115472519[nr] |
| AMEX60DD015854 | LOC112543511[nr] |
| AMEX60DDU001006650 | AMEX60DDU001006650 |
| AMEX60DD020907 | DCTN5 |
| AMEX60DDU001033793 | AMEX60DDU001033793 |
| AMEX60DDU001030680 | AMEX60DDU001030680 |
| AMEX60DD008949 | HSD11B1[nr] |
| AMEX60DDU001022234 | LOC106527161[nr] |
| AMEX60DD032788 | INTS9 |
| AMEX60DD000297 | LOC102250240[nr] |
| AMEX60DDU001026142 | LOC109200410[nr]\|LOC105373926[hs] |
| AMEX60DD029896 | BLOC1S1 |
| AMEX60DD012640 | AMEX60DD012640 |
| AMEX60DDU001014901 | AMEX60DDU001014901 |
| AMEX60DD022015 | AMEX60DD022015 |
| AMEX60DD022790 | AMEX60DD022790 |
| AMEX60DDU001002538 | AMEX60DDU001002538 |
| AMEX60DD036381 | ZFAND3 |
| AMEX60DDU001000291 | AMEX60DDU001000291 |
| AMEX60DD028380 | LOC115473740[nr]\|SULT1B1[hs] |
| AMEX60DDU001031742 | AMEX60DDU001031742 |
| AMEX60DDU001013837 | AMEX60DDU001013837 |
| AMEX60DDU001015963 | LOC115815316[nr] |
| AMEX60DDU001040337 | AMEX60DDU001040337 |
| AMEX60DDU001028028 | AMEX60DDU001028028 |
| AMEX60DDU001013029 | LOC112546943[nr] |
| AMEX60DD040844 | SLC52A2[nr]\|SLC52A1[hs] |
| AMEX60DDU001025890 | AMEX60DDU001025890 |
| AMEX60DDU001014777 | LOC106585550[nr] |
| AMEX60DDU001001112 | AMEX60DDU001001112 |
| AMEX60DDU001025040 | LOC115472519[nr] |
| AMEX60DDU001009854 | AMEX60DDU001009854 |
| AMEX60DD038621 | RELCH |
| AMEX60DDU001016306 | AMEX60DDU001016306 |
| AMEX60DDU001037199 | AMEX60DDU001037199 |
| AMEX60DD055386 | AMEX60DD055386 |
| AMEX60DDU001041377 | AMEX60DDU001041377 |
| AMEX60DDU001036494 | AMEX60DDU001036494 |

| | |
|---|---|
| AMEX60DDU001029850 | AMEX60DDU001029850 |
| AMEX60DDU001032526 | AMEX60DDU001032526 |
| AMEX60DD050466 | LOC112115289[nr]\|SURF1[hs] |
| AMEX60DDU001034541 | AMEX60DDU001034541 |
| AMEX60DD025617 | XELAEV_18012922MG[nr] |
| AMEX60DDU001038757 | LOC112547415[nr] |
| AMEX60DDU001014127 | LOC112543511[nr] |
| AMEX60DDU001012152 | AMEX60DDU001012152 |
| AMEX60DDU001035727 | AMEX60DDU001035727 |
| AMEX60DDU001029916 | GSONMT00055939001[nr] |
| AMEX60DD020520 | SNAP47 |
| AMEX60DDU001014529 | AMEX60DDU001014529 |
| AMEX60DDU001000184 | LOC109111278[nr] |
| AMEX60DD050968 | DPH7 |
| AMEX60DD051961 | LOC108696280[nr]\|LDB3[hs] |
| AMEX60DDU001041251 | AMEX60DDU001041251 |
| AMEX60DDU001013670 | AMEX60DDU001013670 |
| AMEX60DD010459 | LOC115082302[nr]\|TRIM39[hs] |
| AMEX60DD054256 | AMEX60DD054256 |
| AMEX60DD033802 | ZNF292 |
| AMEX60DDU001003979 | LOC112547415[nr] |
| AMEX60DDU001006504 | AMEX60DDU001006504 |
| AMEX60DDU001010762 | AMEX60DDU001010762 |
| AMEX60DD002324 | AMEX60DD002324 |
| AMEX60DD024408 | LOC115100949[nr]\|CAPN1[hs] |
| AMEX60DD024408 | XB5844015.L[PROVISIONAL:CAPN2][nr]\|CAPN1[hs] |
| AMEX60DD024408 | XB5844015.L[PROVISIONAL:CAPN2][nr]\|CAPN2[hs] |
| AMEX60DDU001002987 | AMEX60DDU001002987 |
| AMEX60DD014157 | LOC108796349[nr]\|TMEM59L[hs] |
| AMEX60DDU001024502 | AMEX60DDU001024502 |
| AMEX60DDU001018282 | AMEX60DDU001018282 |
| AMEX60DD040898 | AMEX60DD040898 |
| AMEX60DDU001034617 | LOC102461666[nr] |
| AMEX60DDU001010615 | AMEX60DDU001010615 |
| AMEX60DDU001010797 | AMEX60DDU001010797 |
| AMEX60DDU001038421 | AMEX60DDU001038421 |
| AMEX60DD012954 | GABARAP[nr] |
| AMEX60DD020169 | AMEX60DD020169 |
| AMEX60DDU001041088 | AMEX60DDU001041088 |
| AMEX60DDU001038345 | AMEX60DDU001038345 |
| AMEX60DDU001041904 | BBIP1[nr] |
| AMEX60DD028355 | PAGR1 |
| AMEX60DD004919 | AMEX60DD004919 |
| AMEX60DD045490 | TRMT9B[nr] |
| AMEX60DDU001004270 | AMEX60DDU001004270 |

| | |
| --- | --- |
| AMEX60DDU001021101 | AMEX60DDU001021101 |
| AMEX60DDU001031330 | PARPI_0009853[nr] |
| AMEX60DDU001039441 | LOC107983321[nr] |
| AMEX60DDU001036288 | AMEX60DDU001036288 |
| AMEX60DDU001040530 | LOC108261997[nr] |
| AMEX60DD038921 | AMEX60DD038921 |
| AMEX60DD009600 | AMEX60DD009600 |
| AMEX60DD007540 | TAFA5 |
| AMEX60DDU001031794 | AMEX60DDU001031794 |
| AMEX60DDU001008303 | AMEX60DDU001008303 |
| AMEX60DDU001041192 | AMEX60DDU001041192 |
| AMEX60DDU001041588 | AMEX60DDU001041588 |
| AMEX60DD030271 | LOC108922846[nr] |
| AMEX60DD043999 | ADH5[nr] |
| AMEX60DD045723 | PCDH7 |
| AMEX60DD017383 | LOC102384528[nr] |
| AMEX60DD033115 | LOC115467121[nr]\|OSR1[hs] |
| AMEX60DDU001025328 | AMEX60DDU001025328 |
| AMEX60DD041611 | TPGS2 |
| AMEX60DDU001000658 | AMEX60DDU001000658 |
| AMEX60DDU001034712 | IP6K3[nr] |
| AMEX60DDU001027925 | AMEX60DDU001027925 |
| AMEX60DD024801 | LOC102461666[nr] |
| AMEX60DD046011 | CFAP99 |
| AMEX60DD000517 | AMEX60DD000517 |
| AMEX60DDU001028385 | AMEX60DDU001028385 |
| AMEX60DD044995 | AMEX60DD044995 |
| AMEX60DD039336 | TMX3[hs] |
| AMEX60DD042712 | AMEX60DD042712 |
| AMEX60DD012893 | LOC115088534[nr] |
| AMEX60DDU001020866 | PRDM9 |
| AMEX60DDU001012260 | AMEX60DDU001012260 |
| AMEX60DDU001005604 | AMEX60DDU001005604 |
| AMEX60DDU001016876 | LOC106512576[nr] |
| AMEX60DD024722 | AMEX60DD024722 |
| AMEX60DD044170 | AMEX60DD044170 |
| AMEX60DDU001027343 | PARPI_0027357[nr] |
| AMEX60DD041012 | AMEX60DD041012 |
| AMEX60DD009102 | AMEX60DD009102 |
| AMEX60DD003761 | SECISBP2L |
| AMEX60DDU001029323 | AMEX60DDU001029323 |
| AMEX60DD013696 | AMEX60DD013696 |
| AMEX60DD027420 | AMEX60DD027420 |
| AMEX60DD030198 | AMEX60DD030198 |
| AMEX60DD034952 | SNX9 |

| | |
| --- | --- |
| AMEX60DDU001027207 | AMEX60DDU001027207 |
| AMEX60DD023818 | SSR3 |
| AMEX60DD051226 | LOC106706246[nr] |
| AMEX60DD041904 | CELAPHUS_00018058[nr]\|LMBRD2[hs] |
| AMEX60DDU001003288 | AMEX60DDU001003288 |
| AMEX60DDU001020188 | IP6K3[nr] |
| AMEX60DD036027 | SERTAD4 |
| AMEX60DD011578 | TOGARAM1 |
| AMEX60DDU001029394 | AMEX60DDU001029394 |
| AMEX60DD014994 | LOC108700425[nr] |
| AMEX60DDU001004455 | LOC114595149[nr]\|NAG13[hs] |
| AMEX60DDU001039338 | AMEX60DDU001039338 |
| AMEX60DD037869 | SLC25A14 |
| AMEX60DDU001034803 | AMEX60DDU001034803 |
| AMEX60DDU001015382 | AMEX60DDU001015382 |
| AMEX60DD024379 | LOC115641468[nr] |
| AMEX60DD006568 | AMEX60DD006568 |
| AMEX60DDU001023544 | AMEX60DDU001023544 |
| AMEX60DD008816 | AMEX60DD008816 |
| AMEX60DDU001037362 | AMEX60DDU001037362 |
| AMEX60DD028642 | UY3_04561[nr]\|AAR2[hs] |
| AMEX60DDU001014341 | AMEX60DDU001014341 |
| AMEX60DDU001025579 | IP6K3[nr] |
| AMEX60DDU001002591 | AMEX60DDU001002591 |
| AMEX60DDU001013000 | AMEX60DDU001013000 |
| AMEX60DDU001027195 | AMEX60DDU001027195 |
| AMEX60DD044644 | DKK2.L[nr]\|DKK2[hs] |
| AMEX60DDU001028574 | LOC112543511[nr] |
| AMEX60DD005257 | CREB3L1 |
| AMEX60DD040524 | AMEX60DD040524 |
| AMEX60DD005521 | AMEX60DD005521 |
| AMEX60DDU001003076 | AMEX60DDU001003076 |
| AMEX60DD036689 | LOC107109176[nr] |
| AMEX60DDU001031040 | AMEX60DDU001031040 |
| AMEX60DD043186 | LOC108791711[nr]\|ANXA1[hs] |
| AMEX60DDU001022719 | AMEX60DDU001022719 |
| AMEX60DDU001032324 | LOC115381268[nr] |
| AMEX60DDU001017413 | AMEX60DDU001017413 |
| AMEX60DD048500 | GPM6B |
| AMEX60DDU001004817 | LOC102461666[nr] |
| AMEX60DDU001002010 | AMEX60DDU001002010 |
| AMEX60DDU001026704 | AMEX60DDU001026704 |
| AMEX60DD008836 | CSDE1 |
| AMEX60DD021332 | AMEX60DD021332 |
| AMEX60DDU001018261 | AMEX60DDU001018261 |

| | |
| --- | --- |
| AMEX60DDU001022516 | AMEX60DDU001022516 |
| AMEX60DD027208 | E1301_TTI003913[nr] |
| AMEX60DDU001022784 | LOC115825445[nr] |
| AMEX60DDU001013336 | AMEX60DDU001013336 |
| AMEX60DD027868 | AMEX60DD027868 |
| AMEX60DD013818 | LOC106536195[nr] |
| AMEX60DD026715 | GSTK1[hs] |
| AMEX60DD015718 | CRABP2 |
| AMEX60DD007346 | CELAPHUS_00009401[nr]\|P2RX3[hs] |
| AMEX60DD000892 | PITPNB |
| AMEX60DD012162 | XELAEV_18039998MG[nr] |
| AMEX60DDU001037563 | LOC115094109[nr]\|HARBI1[hs] |
| AMEX60DD007850 | AMEX60DD007850 |
| AMEX60DDU001028346 | AMEX60DDU001028346 |
| AMEX60DD036503 | AMEX60DD036503 |
| AMEX60DD014636 | LOC114595135[nr]\|ZNF91[hs] |
| AMEX60DDU001030147 | LOC115470590[nr]\|HARBI1[hs] |
| AMEX60DDU001020831 | LOC114467932[nr] |
| AMEX60DD050536 | AMEX60DD050536 |
| AMEX60DDU001008946 | AMEX60DDU001008946 |
| AMEX60DD013045 | AMEX60DD013045 |
| AMEX60DD013089 | AMEX60DD013089 |
| AMEX60DD013830 | AMEX60DD013830 |
| AMEX60DD014117 | AMEX60DD014117 |
| AMEX60DD013817 | LOC115097705[nr] |
| AMEX60DDU001004772 | LOC112547415[nr] |
| AMEX60DDU001005594 | AMEX60DDU001005594 |
| AMEX60DD056787 | AMEX60DD056787 |
| AMEX60DD040807 | LOC106486693[nr]\|NUGGC[hs] |
| AMEX60DDU001027921 | AMEX60DDU001027921 |
| AMEX60DD040403 | MRPL13 |
| AMEX60DD024418 | SLC8A2[hs] |
| AMEX60DDU001019697 | AMEX60DDU001019697 |
| AMEX60DD017401 | LOC115080763[nr] |
| AMEX60DD014324 | AMEX60DD014324 |
| AMEX60DD049464 | MSANTD4 |
| AMEX60DD027798 | LOC115777477[nr]\|ENV[hs] |
| AMEX60DD041764 | LOC115462888[nr]\|MEX3C[hs] |
| AMEX60DD010959 | AMEX60DD010959 |
| AMEX60DD018159 | AMEX60DD018159 |
| AMEX60DDU001033071 | AMEX60DDU001033071 |
| AMEX60DDU001017311 | AMEX60DDU001017311 |
| AMEX60DD036900 | ARAP1 |
| AMEX60DD017596 | AMEX60DD017596 |
| AMEX60DDU001026140 | AB205_0134110[nr] |

| | |
|---|---|
| AMEX60DDU001015945 | LOC112545447[nr] |
| AMEX60DDU001020841 | AMEX60DDU001020841 |
| AMEX60DD051163 | AMEX60DD051163 |
| AMEX60DD015129 | AMEX60DD015129 |
| AMEX60DDU001035627 | AMEX60DDU001035627 |
| AMEX60DD048867 | AMEX60DD048867 |
| AMEX60DDU001002860 | AAES_134846[nr]\|DENND6B[hs] |
| AMEX60DDU001006561 | AMEX60DDU001006561 |
| AMEX60DD031393 | LOC104625639[nr]\|TBC1D16[hs] |
| AMEX60DD022023 | DR999_PMT14466[nr]\|ULK4[hs] |
| AMEX60DDU001024208 | AMEX60DDU001024208 |
| AMEX60DD025739 | LOC115475944[nr]\|UTS2R[hs] |
| AMEX60DDU001025285 | AMEX60DDU001025285 |
| AMEX60DDU001008538 | LOC115787981[nr]\|ENV[hs] |
| AMEX60DDU001036211 | AMEX60DDU001036211 |
| AMEX60DD008795 | LHFPL5[nr]\|LHFPL3[hs] |
| AMEX60DD022095 | AMEX60DD022095 |
| AMEX60DDU001034105 | LOC108698892[nr]\|NYNRIN[hs] |
| AMEX60DDU001014163 | AMEX60DDU001014163 |
| AMEX60DD034048 | AMEX60DD034048 |
| AMEX60DDU001007869 | AMEX60DDU001007869 |
| AMEX60DDU001028894 | AMEX60DDU001028894 |
| AMEX60DD031919 | TRIR |
| AMEX60DDU001019065 | AMEX60DDU001019065 |
| AMEX60DD016416 | LOC105945665[nr]\|SSC5D[hs] |
| AMEX60DDU001011963 | LOC109975224[nr] |
| AMEX60DDU001018525 | AMEX60DDU001018525 |
| AMEX60DD053897 | SCN2B |
| AMEX60DD022198 | SRI[nr] |
| AMEX60DD031309 | AMEX60DD031309 |
| AMEX60DD021950 | HOXA5 |
| AMEX60DDU001013378 | AMEX60DDU001013378 |
| AMEX60DDU001025803 | LOC107378481[nr] |
| AMEX60DD033292 | LOC104517224[nr]\|KIDINS220[hs] |
| AMEX60DDU001000024 | AMEX60DDU001000024 |
| AMEX60DDU001000109 | AMEX60DDU001000109 |
| AMEX60DD007980 | AMEX60DD007980 |
| AMEX60DDU001020134 | AMEX60DDU001020134 |
| AMEX60DDU001035814 | AMEX60DDU001035814 |
| AMEX60DD007485 | RCG59216[nr]\|MUC19[hs] |
| AMEX60DDU001026973 | AMEX60DDU001026973 |
| AMEX60DDU001037488 | LOC106703295[nr] |
| AMEX60DDU001013739 | LOC102352108[nr] |
| AMEX60DDU001002391 | AMEX60DDU001002391 |
| AMEX60DD055346 | LRRC3 |

| | |
|---|---|
| AMEX60DD023571 | LOC108923424[nr]\|ARL8B[hs] |
| AMEX60DDU001002661 | AMEX60DDU001002661 |
| AMEX60DDU001040208 | LOC106731654[nr] |
| AMEX60DDU001006798 | LOC114430585[nr] |
| AMEX60DD039882 | LACTB2 |
| AMEX60DD008948 | HSD11B1[nr] |
| AMEX60DDU001024761 | AMEX60DDU001024761 |
| AMEX60DDU001029827 | AMEX60DDU001029827 |
| AMEX60DDU001015895 | AMEX60DDU001015895 |
| AMEX60DDU001015847 | AMEX60DDU001015847 |
| AMEX60DD036289 | DNAH14 |
| AMEX60DD029931 | RPS26[nr]\|LOC100996747[hs] |
| AMEX60DD013191 | AMEX60DD013191 |
| AMEX60DD013681 | AMEX60DD013681 |
| AMEX60DD014924 | AMEX60DD014924 |
| AMEX60DD056676 | LOC110070407[nr]\|ZNF268[hs] |
| AMEX60DD043715 | AMEX60DD043715 |
| AMEX60DD021959 | AMEX60DD021959 |
| AMEX60DD032843 | AMEX60DD032843 |
| AMEX60DDU001020354 | AMEX60DDU001020354 |
| AMEX60DDU001022945 | LOC115090287[nr] |
| AMEX60DDU001005392 | AMEX60DDU001005392 |
| AMEX60DDU001039374 | AMEX60DDU001039374 |
| AMEX60DD023936 | AMEX60DD023936 |
| AMEX60DDU001028593 | LOC114469991[nr]\|ENV[hs] |
| AMEX60DDU001021776 | AMEX60DDU001021776 |
| AMEX60DD019093 | LOC112843268[nr] |
| AMEX60DDU001022873 | AMEX60DDU001022873 |
| AMEX60DDU001019900 | AMEX60DDU001019900 |
| AMEX60DDU001016997 | AMEX60DDU001016997 |
| AMEX60DD026030 | AMEX60DD026030 |
| AMEX60DD038045 | HERPUD2 |
| AMEX60DD026885 | TNFRSF1A[nr] |
| AMEX60DDU001026724 | AMEX60DDU001026724 |
| AMEX60DD049314 | MTMR6 |
| AMEX60DD000259 | LOC109312801[nr]\|SBSPON[hs] |
| AMEX60DD040874 | AMEX60DD040874 |
| AMEX60DDU001017271 | AMEX60DDU001017271 |
| AMEX60DD006630 | CWF19L1 |
| AMEX60DD023070 | PRDM9 |
| AMEX60DD007040 | LOC104466541[nr] |
| AMEX60DDU001032961 | LOC111947635[nr] |
| AMEX60DDU001015256 | LOC106731944[nr] |
| AMEX60DDU001031250 | AMEX60DDU001031250 |
| AMEX60DDU001019820 | AMEX60DDU001019820 |

| | |
|---|---|
| AMEX60DDU001008392 | AMEX60DDU001008392 |
| AMEX60DDU001034523 | AMEX60DDU001034523 |
| AMEX60DDU001019946 | AMEX60DDU001019946 |
| AMEX60DD000776 | MMAB |
| AMEX60DDU001034936 | AMEX60DDU001034936 |
| AMEX60DDU001014263 | AMEX60DDU001014263 |
| AMEX60DD027826 | SNCB |
| AMEX60DDU001019338 | LOC114645493[nr]\|ERV3-2[hs] |
| AMEX60DDU001019811 | AMEX60DDU001019811 |
| AMEX60DDU001038914 | LOC115088534[nr]\|HARBI1[hs] |
| AMEX60DD002904 | AMEX60DD002904 |
| AMEX60DD011216 | AMEX60DD011216 |
| AMEX60DDU001030175 | LOC108697507[nr] |
| AMEX60DDU001022354 | HGFAC[nr] |
| AMEX60DDU001016559 | AMEX60DDU001016559 |
| AMEX60DDU001034571 | AMEX60DDU001034571 |
| AMEX60DDU001016670 | UY3_10192[nr] |
| AMEX60DD010074 | TTC25 |
| AMEX60DDU001015914 | AMEX60DDU001015914 |
| AMEX60DDU001036277 | AMEX60DDU001036277 |
| AMEX60DDU001027912 | AMEX60DDU001027912 |
| AMEX60DDU001003837 | LOC106538964[nr] |
| AMEX60DDU001039714 | AMEX60DDU001039714 |
| AMEX60DDU001004866 | AMEX60DDU001004866 |
| AMEX60DD023600 | LOC108698892[nr]\|NYNRIN[hs] |
| AMEX60DDU001037950 | AMEX60DDU001037950 |
| AMEX60DDU001038098 | LOC102367500[nr] |
| AMEX60DD019118 | AMEX60DD019118 |
| AMEX60DD017659 | AMEX60DD017659 |
| AMEX60DD052374 | SZRD1 |
| AMEX60DDU001012568 | D4764_04G0010440[nr] |
| AMEX60DDU001015188 | AMEX60DDU001015188 |
| AMEX60DD034768 | RBBP9 |
| AMEX60DDU001022022 | AMEX60DDU001022022 |
| AMEX60DD024441 | NOP53 |
| AMEX60DD002992 | AMEX60DD002992 |
| AMEX60DDU001016600 | AMEX60DDU001016600 |
| AMEX60DD038050 | AMEX60DD038050 |
| AMEX60DD054834 | FLOT2 |
| AMEX60DDU001009525 | AMEX60DDU001009525 |
| AMEX60DD002662 | LOC115478870[nr]\|GPC5[hs] |
| AMEX60DD038292 | LOC115469663[nr]\|HARBI1[hs] |
| AMEX60DD011313 | LOC115089710[nr]\|CYP46A1[hs] |
| AMEX60DD003879 | AMEX60DD003879 |
| AMEX60DD055758 | AMEX60DD055758 |

| | |
|---|---|
| AMEX60DD029237 | TAB1 |
| AMEX60DD049073 | LOC104557666[nr]\|GTF2F2[hs] |
| AMEX60DDU001033903 | AFF4.S[nr] |
| AMEX60DDU001023713 | AMEX60DDU001023713 |
| AMEX60DDU001017587 | AMEX60DDU001017587 |
| AMEX60DD053413 | LOC115094265[nr]\|ZNF248[hs] |
| AMEX60DDU001000321 | UY3_00202[nr] |
| AMEX60DDU001008101 | LOC115470720[nr] |
| AMEX60DDU001028959 | AMEX60DDU001028959 |
| AMEX60DDU001002664 | LOC112547415[nr] |
| AMEX60DD030487 | SLC25A17 |
| AMEX60DDU001001855 | AMEX60DDU001001855 |
| AMEX60DDU001038055 | D4764_0190140[nr] |
| AMEX60DD042493 | RPS23 |
| AMEX60DDU001035008 | AMEX60DDU001035008 |
| AMEX60DD015444 | RPS15 |
| AMEX60DDU001015381 | AMEX60DDU001015381 |
| AMEX60DD049510 | YAP1 |
| AMEX60DDU001035897 | AMEX60DDU001035897 |
| AMEX60DDU001006921 | AMEX60DDU001006921 |
| AMEX60DD052426 | VSTM4 |
| AMEX60DDU001039064 | AMEX60DDU001039064 |
| AMEX60DDU001001639 | AMEX60DDU001001639 |
| AMEX60DDU001000021 | LOC106733090[nr] |
| AMEX60DD028839 | AFF4 |
| AMEX60DD033723 | DOP1A |
| AMEX60DDU001036116 | AMEX60DDU001036116 |
| AMEX60DDU001034725 | AMEX60DDU001034725 |
| AMEX60DDU001031651 | AMEX60DDU001031651 |
| AMEX60DDU001009691 | LOC102461666[nr] |
| AMEX60DDU001021657 | AMEX60DDU001021657 |
| AMEX60DDU001037924 | AMEX60DDU001037924 |
| AMEX60DDU001033508 | AMEX60DDU001033508 |
| AMEX60DD001272 | AMEX60DD001272 |
| AMEX60DD028598 | ZHX3 |
| AMEX60DDU001039153 | AMEX60DDU001039153 |
| AMEX60DDU001020126 | SPECC1[nr] |
| AMEX60DD051037 | AMEX60DD051037 |
| AMEX60DDU001003499 | AMEX60DDU001003499 |
| AMEX60DD013266 | VMD2[nr] |
| AMEX60DDU001029592 | LOC113655813[nr] |
| AMEX60DDU001009956 | AMEX60DDU001009956 |
| AMEX60DDU001032478 | AMEX60DDU001032478 |
| AMEX60DD042344 | L1-RT[nr] |
| AMEX60DD040024 | MONAX_5E011678[nr]\|E2F5[hs] |

| | |
|---|---|
| AMEX60DDU001003368 | AMEX60DDU001003368 |
| AMEX60DD012353 | LOC114595130[nr]\|ZNF850[hs] |
| AMEX60DDU001006732 | AMEX60DDU001006732 |
| AMEX60DD029180 | POLR3H |
| AMEX60DD040481 | TRIB1[nr] |
| AMEX60DD001637 | AMEX60DD001637 |
| AMEX60DDU001018553 | AMEX60DDU001018553 |
| AMEX60DD031776 | N323_02462[nr]\|SLC27A1[hs] |
| AMEX60DD037468 | LOC110541124[nr]\|SLC9A6[hs] |
| AMEX60DDU001006936 | AMEX60DDU001006936 |
| AMEX60DD008684 | PARPI_0003812[nr]\|SRSF3[hs] |
| AMEX60DDU001015417 | PARPI_0007370[nr] |
| AMEX60DDU001002686 | DHX36.S[nr] |
| AMEX60DDU001000403 | LOC109110470[nr] |
| AMEX60DDU001031872 | AMEX60DDU001031872 |
| AMEX60DD050887 | LOC115472526[nr] |
| AMEX60DDU001009692 | AMEX60DDU001009692 |
| AMEX60DD050241 | AMEX60DD050241 |
| AMEX60DDU001022597 | AMEX60DDU001022597 |
| AMEX60DD047971 | RAI2[nr] |
| AMEX60DDU001002348 | LOC106733090[nr] |
| AMEX60DD038500 | TPMT[nr] |
| AMEX60DDU001011200 | LOC112547415[nr] |
| AMEX60DDU001006198 | AMEX60DDU001006198 |
| AMEX60DD012772 | SOX19[nr] |
| AMEX60DD055769 | LOC100936752[nr] |
| AMEX60DDU001026095 | AMEX60DDU001026095 |
| AMEX60DDU001007404 | LOC102202539[nr] |
| AMEX60DDU001007393 | AMEX60DDU001007393 |
| AMEX60DDU001021593 | AMEX60DDU001021593 |
| AMEX60DDU001007438 | AMEX60DDU001007438 |
| AMEX60DD030276 | NDUFA2.L[nr]\|NDUFA2[hs] |
| AMEX60DD000033 | GLT1D1 |
| AMEX60DD030863 | AMEX60DD030863 |
| AMEX60DD041906 | LMBRD2 |
| AMEX60DDU001003272 | AMEX60DDU001003272 |
| AMEX60DD042594 | SLF1 |
| AMEX60DD010143 | LOC115087353[nr]\|ARF3[hs] |
| AMEX60DDU001020983 | LOC109048574[nr] |
| AMEX60DDU001012241 | D9C73_028124[nr] |
| AMEX60DDU001026009 | AMEX60DDU001026009 |
| AMEX60DD039907 | RPL7 |
| AMEX60DDU001008297 | AMEX60DDU001008297 |
| AMEX60DDU001041422 | AMEX60DDU001041422 |
| AMEX60DD005074 | CD59 |

| | |
| --- | --- |
| AMEX60DD009643 | RDM1 |
| AMEX60DD053285 | TACC2 |
| AMEX60DDU001019848 | AMEX60DDU001019848 |
| AMEX60DDU001039725 | AMEX60DDU001039725 |
| AMEX60DD012392 | ZFP2 |
| AMEX60DDU001004364 | AMEX60DDU001004364 |
| AMEX60DD037312 | MAMLD1 |
| AMEX60DDU001015233 | AMEX60DDU001015233 |
| AMEX60DDU001021775 | AMEX60DDU001021775 |
| AMEX60DD017731 | AKTIP |
| AMEX60DD053348 | EOD39_8854[nr] |
| AMEX60DD039989 | PAG1 |
| AMEX60DDU001028348 | AMEX60DDU001028348 |
| AMEX60DD020599 | ITPRIPL2 |
| AMEX60DD027061 | AMEX60DD027061 |
| AMEX60DD032029 | MAN2B1 |
| AMEX60DD040358 | AMEX60DD040358 |
| AMEX60DD028979 | AMEX60DD028979 |
| AMEX60DD026649 | LOC102568417[nr] |
| AMEX60DDU001033375 | AMEX60DDU001033375 |
| AMEX60DD031105 | RPS12 |
| AMEX60DDU001029500 | AMEX60DDU001029500 |
| AMEX60DD007874 | LOC115098959[nr]\|CTTN[hs] |
| AMEX60DD010507 | AMEX60DD010507 |
| AMEX60DDU001032735 | AMEX60DDU001032735 |
| AMEX60DDU001034771 | AMEX60DDU001034771 |
| AMEX60DD054605 | USP32.L[nr]\|USP32[hs] |
| AMEX60DDU001018482 | LOC104943421[nr]\|RTL1[hs] |
| AMEX60DD027086 | TNFRSF6B |
| AMEX60DDU001005848 | AMEX60DDU001005848 |
| AMEX60DD036015 | TBCC |
| AMEX60DDU001013718 | AMEX60DDU001013718 |
| AMEX60DDU001015582 | AMEX60DDU001015582 |
| AMEX60DD054143 | LOC106704867[nr] |
| AMEX60DDU001018708 | AMEX60DDU001018708 |
| AMEX60DDU001029731 | AMEX60DDU001029731 |
| AMEX60DD004263 | CTDSPL2 |
| AMEX60DD027296 | VMD2[nr] |
| AMEX60DD043974 | CENPC |
| AMEX60DDU001004539 | LOC101944505[nr] |
| AMEX60DDU001035836 | LOC102461666[nr] |
| AMEX60DDU001003853 | AMEX60DDU001003853 |
| AMEX60DD038879 | MPPE1 |
| AMEX60DD030889 | AMEX60DD030889 |
| AMEX60DD036825 | LOC115388170[nr] |

| | |
|---|---|
| AMEX60DDU001026494 | AMEX60DDU001026494 |
| AMEX60DD012468 | AMEX60DD012468 |
| AMEX60DD043898 | LLAP_11075[nr]\|UAP1L1[hs] |
| AMEX60DDU001027347 | AMEX60DDU001027347 |
| AMEX60DDU001011668 | AMEX60DDU001011668 |
| AMEX60DD042983 | CKS2 |
| AMEX60DDU001005775 | AMEX60DDU001005775 |
| AMEX60DDU001032967 | AMEX60DDU001032967 |
| AMEX60DDU001024164 | AMEX60DDU001024164 |
| AMEX60DD000301 | LOC111092690[nr] |
| AMEX60DDU001014738 | AMEX60DDU001014738 |
| AMEX60DDU001034489 | AMEX60DDU001034489 |
| AMEX60DDU001037112 | SEAAT5B[nr] |
| AMEX60DDU001003220 | AMEX60DDU001003220 |
| AMEX60DD002011 | AMEX60DD002011 |
| AMEX60DDU001034245 | AMEX60DDU001034245 |
| AMEX60DDU001027363 | LOC112842973[nr] |
| AMEX60DDU001033367 | AMEX60DDU001033367 |
| AMEX60DDU001015102 | AMEX60DDU001015102 |
| AMEX60DD029173 | AMEX60DD029173 |
| AMEX60DDU001016991 | LOC102461666[nr] |
| AMEX60DD022455 | LRRC72 |
| AMEX60DD043761 | NRG1 |
| AMEX60DDU001021805 | AMEX60DDU001021805 |
| AMEX60DD025675 | LOC107982656[nr] |
| AMEX60DDU001041240 | AMEX60DDU001041240 |
| AMEX60DDU001013157 | AMEX60DDU001013157 |
| AMEX60DDU001013635 | LOC109072652[nr] |
| AMEX60DD018844 | CDC14A |
| AMEX60DDU001008388 | AMEX60DDU001008388 |
| AMEX60DD002636 | ATG16L1 |
| AMEX60DD036598 | LOC106702273[nr] |
| AMEX60DDU001003142 | AMEX60DDU001003142 |
| AMEX60DD020730 | LOC115393416[nr] |
| AMEX60DD011899 | TTC9 |
| AMEX60DD025154 | BBS1 |
| AMEX60DD053149 | AMEX60DD053149 |
| AMEX60DDU001018489 | AMEX60DDU001018489 |
| AMEX60DD020133 | LOC114202369[nr]\|ZNF84[hs] |
| AMEX60DD036574 | GNMT |
| AMEX60DD004786 | VMD2[nr] |
| AMEX60DDU001000474 | D9C73_028124[nr] |
| AMEX60DD053322 | DMBT1L1[nr]\|DMBT1[hs] |
| AMEX60DD034432 | ACOXL |
| AMEX60DDU001041977 | POL[nr] |

| | |
| --- | --- |
| AMEX60DD045929 | TADA2B |
| AMEX60DDU001021155 | AMEX60DDU001021155 |
| AMEX60DDU001023367 | AMEX60DDU001023367 |
| AMEX60DDU001032720 | AMEX60DDU001032720 |
| AMEX60DDU001008128 | TIMM8B |
| AMEX60DD038357 | AMEX60DD038357 |
| AMEX60DD054086 | AMEX60DD054086 |
| AMEX60DDU001017835 | AMEX60DDU001017835 |
| AMEX60DDU001035888 | LOC109111278[nr] |
| AMEX60DD051835 | AMEX60DD051835 |
| AMEX60DDU001000941 | AMEX60DDU001000941 |
| AMEX60DD007988 | LRRC4 |
| AMEX60DDU001016773 | AMEX60DDU001016773 |
| AMEX60DDU001016635 | LOC106578354[nr] |
| AMEX60DDU001033039 | AMEX60DDU001033039 |
| AMEX60DDU001040574 | DNTS_016476[nr] |
| AMEX60DD000913 | INPP5J |
| AMEX60DDU001012852 | AMEX60DDU001012852 |
| AMEX60DDU001020475 | AMEX60DDU001020475 |
| AMEX60DDU001001233 | AMEX60DDU001001233 |
| AMEX60DD025191 | AMEX60DD025191 |
| AMEX60DD054396 | AMEX60DD054396 |
| AMEX60DDU001024442 | AMEX60DDU001024442 |
| AMEX60DDU001019713 | LOC106555376[nr] |
| AMEX60DD026849 | AMEX60DD026849 |
| AMEX60DD037674 | TNMD |
| AMEX60DD033267 | GRHL1 |
| AMEX60DD031374 | RNF213[nr]\|KIAA1618[hs] |
| AMEX60DDU001041933 | PARPI_0014716[nr] |
| AMEX60DD043759 | LOC108799431[nr] |
| AMEX60DDU001035927 | LOC106733090[nr] |
| AMEX60DD001824 | GFM1 |
| AMEX60DD023530 | AMEX60DD023530 |
| AMEX60DD003652 | AMEX60DD003652 |
| AMEX60DD035535 | AMEX60DD035535 |
| AMEX60DD040074 | AMEX60DD040074 |
| AMEX60DD049054 | LCP1 |
| AMEX60DD021088 | AMEX60DD021088 |
| AMEX60DD020604 | COQ7 |
| AMEX60DDU001025123 | AMEX60DDU001025123 |
| AMEX60DDU001017792 | PARPI_0019488[nr] |
| AMEX60DDU001024728 | LOC102447707[nr] |
| AMEX60DD054593 | CLUH |
| AMEX60DDU001006347 | AMEX60DDU001006347 |
| AMEX60DD001347 | LOC115092844[nr] |

| | |
| --- | --- |
| AMEX60DD047950 | CTPS2[nr] |
| AMEX60DDU001034841 | AMEX60DDU001034841 |
| AMEX60DD032344 | AMEX60DD032344 |
| AMEX60DDU001030895 | AMEX60DDU001030895 |
| AMEX60DD006460 | PRR5 |
| AMEX60DDU001013040 | AMEX60DDU001013040 |
| AMEX60DD049210 | DCLK1 |
| AMEX60DD011581 | C4H14ORF28[nr]\|C14ORF28[hs] |
| AMEX60DDU001039185 | AMEX60DDU001039185 |
| AMEX60DDU001004357 | AMEX60DDU001004357 |
| AMEX60DD033489 | TIMELESS |
| AMEX60DD047078 | AMEX60DD047078 |
| AMEX60DD001369 | TCF7L1 |
| AMEX60DDU001039873 | LOC102461666[nr] |
| AMEX60DD002932 | LOC115092830[nr]\|TACR1[hs] |
| AMEX60DD007248 | TMEM132A |
| AMEX60DDU001007331 | AMEX60DDU001007331 |
| AMEX60DDU001035325 | AMEX60DDU001035325 |
| AMEX60DDU001010157 | AMEX60DDU001010157 |
| AMEX60DD045579 | SLAIN2 |
| AMEX60DDU001008171 | AMEX60DDU001008171 |
| AMEX60DDU001005215 | AMEX60DDU001005215 |
| AMEX60DDU001028111 | AMEX60DDU001028111 |
| AMEX60DD018798 | AMEX60DD018798 |
| AMEX60DD015305 | AMEX60DD015305 |
| AMEX60DDU001004391 | AMEX60DDU001004391 |
| AMEX60DD033963 | N337_02672[nr]\|GABRR2[hs] |
| AMEX60DDU001041265 | AMEX60DDU001041265 |
| AMEX60DD052520 | ANKRD22 |
| AMEX60DDU001004478 | AMEX60DDU001004478 |
| AMEX60DDU001001760 | AMEX60DDU001001760 |
| AMEX60DD050488 | LOC112546943[nr] |
| AMEX60DDU001008685 | Y1Q_0004110[nr]\|ERV3-2[hs] |
| AMEX60DDU001015572 | AMEX60DDU001015572 |
| AMEX60DD051823 | AMEX60DD051823 |
| AMEX60DD006064 | IQCC |
| AMEX60DD007079 | MRPS33 |
| AMEX60DD026773 | C1S |
| AMEX60DDU001028948 | LOC108701822[nr] |
| AMEX60DDU001006345 | AMEX60DDU001006345 |
| AMEX60DD019590 | SCP2 |
| AMEX60DDU001003337 | AMEX60DDU001003337 |
| AMEX60DDU001009256 | LOC115435304[nr]\|DPY19L1[hs] |
| AMEX60DDU001033390 | LOC115098268[nr] |
| AMEX60DD024787 | TBCB |

| | |
|---|---|
| AMEX60DD027991 | DPX16_3403[nr] |
| AMEX60DDU001015560 | AMEX60DDU001015560 |
| AMEX60DDU001019555 | AMEX60DDU001019555 |
| AMEX60DDU001025408 | AMEX60DDU001025408 |
| AMEX60DD030272 | AMEX60DD030272 |
| AMEX60DD035992 | MTA3 |
| AMEX60DD039802 | NKAIN3 |
| AMEX60DDU001029859 | AMEX60DDU001029859 |
| AMEX60DD009133 | LOC102365725[nr]\|CHIT1[hs] |
| AMEX60DDU001002396 | AMEX60DDU001002396 |
| AMEX60DDU001010936 | AMEX60DDU001010936 |
| AMEX60DD015751 | EIF3F |
| AMEX60DDU001002684 | AMEX60DDU001002684 |
| AMEX60DD052415 | ERCC6 |
| AMEX60DDU001015229 | AMEX60DDU001015229 |
| AMEX60DDU001014624 | LOC115251112[nr]\|LOC105373926[hs] |
| AMEX60DD049263 | KATNAL1 |
| AMEX60DDU001041492 | LOC115151306[nr] |
| AMEX60DD011731 | LOC116153375[nr] |
| AMEX60DDU001008234 | AMEX60DDU001008234 |
| AMEX60DDU001026262 | AMEX60DDU001026262 |
| AMEX60DD018498 | CDH1D[nr] |
| AMEX60DDU001019530 | AMEX60DDU001019530 |
| AMEX60DDU001041134 | LOC115422500[nr]\|HARBI1[hs] |
| AMEX60DD002994 | KCTD9 |
| AMEX60DDU001031844 | AMEX60DDU001031844 |
| AMEX60DDU001032843 | LOC106705746[nr]\|LOC105373926[hs] |
| AMEX60DD044369 | AMEX60DD044369 |
| AMEX60DD030428 | AMEX60DD030428 |
| AMEX60DD034731 | AMEX60DD034731 |
| AMEX60DD021343 | XYLB |
| AMEX60DDU001001151 | AMEX60DDU001001151 |
| AMEX60DDU001014128 | LOC115098268[nr] |
| AMEX60DDU001000218 | AMEX60DDU001000218 |
| AMEX60DD005194 | AMEX60DD005194 |
| AMEX60DDU001033101 | AMEX60DDU001033101 |
| AMEX60DD007271 | AMEX60DD007271 |
| AMEX60DDU001006100 | LOC103177600[nr]\|ERV3-2[hs] |
| AMEX60DDU001026729 | AMEX60DDU001026729 |
| AMEX60DDU001011673 | AMEX60DDU001011673 |
| AMEX60DD038449 | RPL18 |
| AMEX60DDU001033043 | AMEX60DDU001033043 |
| AMEX60DDU001006647 | AMEX60DDU001006647 |
| AMEX60DDU001014293 | AMEX60DDU001014293 |
| AMEX60DDU001013672 | AMEX60DDU001013672 |

| | |
| --- | --- |
| AMEX60DDU001005723 | LOC112547415[nr] |
| AMEX60DD053429 | LOC108803380[nr]\|PRDM9[hs] |
| AMEX60DDU001039057 | D4764_20G0003880[nr] |
| AMEX60DD013553 | STK11 |
| AMEX60DD046977 | LOC115087353[nr]\|ARF1[hs] |
| AMEX60DD014963 | NDUFA7 |
| AMEX60DDU001024840 | AMEX60DDU001024840 |
| AMEX60DDU001038879 | LOC500960[nr] |
| AMEX60DDU001009732 | VMD2[nr] |
| AMEX60DD006037 | AMEX60DD006037 |
| AMEX60DDU001030693 | AMEX60DDU001030693 |
| AMEX60DD002780 | LOC101945237[nr]\|COL6A6[hs] |
| AMEX60DD053623 | XELAEV_18037320MG[nr]\|ST3GAL4[hs] |
| AMEX60DD015844 | LOC106702022[nr]\|ERV3-1[hs] |
| AMEX60DDU001010968 | AMEX60DDU001010968 |
| AMEX60DD045453 | PCM1 |
| AMEX60DDU001000189 | AMEX60DDU001000189 |
| AMEX60DDU001021903 | LOC102461666[nr] |
| AMEX60DDU001019013 | ORF2P[nr] |
| AMEX60DD053830 | THY1 |
| AMEX60DD020295 | TFAP4 |
| AMEX60DDU001033572 | PARPI_0017429[nr] |
| AMEX60DD047593 | KDM6A |
| AMEX60DDU001010715 | AMEX60DDU001010715 |
| AMEX60DDU001010912 | AMEX60DDU001010912 |
| AMEX60DD005959 | SFPQ |
| AMEX60DDU001014103 | LOC115821221[nr] |
| AMEX60DDU001032732 | AMEX60DDU001032732 |
| AMEX60DDU001020238 | POL[nr] |
| AMEX60DDU001010845 | LOC101944505[nr] |
| AMEX60DD031339 | AMEX60DD031339 |
| AMEX60DD047519 | AMEX60DD047519 |
| AMEX60DD042796 | LOC101944505[nr] |
| AMEX60DDU001035610 | AMEX60DDU001035610 |
| AMEX60DD002186 | WDFY1 |
| AMEX60DDU001014336 | AMEX60DDU001014336 |
| AMEX60DD006973 | LRP6 |
| AMEX60DDU001012381 | EPR50_G00110450[nr] |
| AMEX60DDU001006202 | ASZ78_007326[nr] |
| AMEX60DD009380 | VH7.15M[nr]\|VH333[hs] |
| AMEX60DDU001027944 | AMEX60DDU001027944 |
| AMEX60DD006911 | WNT-5B[nr]\|WNT5B[hs] |
| AMEX60DD010639 | LOC115468190[nr]\|TRIM27[hs] |
| AMEX60DD018866 | PRKACB |
| AMEX60DDU001007917 | AMEX60DDU001007917 |

| | |
|---|---|
| AMEX60DDU001014323 | AMEX60DDU001014323 |
| AMEX60DD005525 | TAF12 |
| AMEX60DD056137 | PTPN4 |
| AMEX60DDU001007925 | AMEX60DDU001007925 |
| AMEX60DDU001004882 | AMEX60DDU001004882 |
| AMEX60DD035842 | LOC115075329[nr]\|PRG2[hs] |
| AMEX60DDU001037060 | LOC100130764 |
| AMEX60DDU001010819 | AMEX60DDU001010819 |
| AMEX60DDU001002099 | AMEX60DDU001002099 |
| AMEX60DDU001020513 | LOC106731654[nr] |
| AMEX60DDU001030588 | AMEX60DDU001030588 |
| AMEX60DDU001003318 | GSONMT00047382001[nr] |
| AMEX60DDU001020514 | AMEX60DDU001020514 |
| AMEX60DD027809 | FAF2 |
| AMEX60DD040986 | AMEX60DD040986 |
| AMEX60DDU001037235 | AMEX60DDU001037235 |
| AMEX60DD031683 | AMEX60DD031683 |
| AMEX60DD028113 | PHGDH[nr] |
| AMEX60DDU001001021 | AMEX60DDU001001021 |
| AMEX60DDU001007722 | LOC115088534[nr] |
| AMEX60DDU001031437 | LOC106702273[nr] |
| AMEX60DDU001010465 | AMEX60DDU001010465 |
| AMEX60DDU001021866 | AMEX60DDU001021866 |
| AMEX60DD003808 | AMEX60DD003808 |
| AMEX60DDU001003058 | LOC109951735[nr] |
| AMEX60DDU001005996 | AMEX60DDU001005996 |
| AMEX60DDU001040248 | AMEX60DDU001040248 |
| AMEX60DDU001014681 | AMEX60DDU001014681 |
| AMEX60DD032442 | LOC115094715[nr]\|ZNF22[hs] |
| AMEX60DDU001038253 | AMEX60DDU001038253 |
| AMEX60DDU001029139 | ROHU_010238[nr] |
| AMEX60DDU001030083 | AMEX60DDU001030083 |
| AMEX60DDU001000283 | LOC106598548[nr]\|ANKRD28[hs] |
| AMEX60DDU001030664 | AMEX60DDU001030664 |
| AMEX60DDU001015158 | AMEX60DDU001015158 |
| AMEX60DD022521 | PIN4.L[nr]\|PIN4[hs] |
| AMEX60DDU001037016 | LOC115468282[nr]\|TRIM39[hs] |
| AMEX60DDU001032400 | AMEX60DDU001032400 |
| AMEX60DD019380 | ITGB3BP |
| AMEX60DD045955 | ACOX3 |
| AMEX60DD012937 | GPS2 |
| AMEX60DD036597 | AMEX60DD036597 |
| AMEX60DD010666 | AMEX60DD010666 |
| AMEX60DDU001031960 | AMEX60DDU001031960 |
| AMEX60DD022252 | AMEX60DD022252 |

| | |
|---|---|
| AMEX60DD022599 | AMEX60DD022599 |
| AMEX60DD001073 | RNFT2 |
| AMEX60DDU001020740 | AMEX60DDU001020740 |
| AMEX60DD012090 | EOD39_13800[nr] |
| AMEX60DDU001020231 | AMEX60DDU001020231 |
| AMEX60DDU001039378 | AMEX60DDU001039378 |
| AMEX60DD009449 | CHD8 |
| AMEX60DDU001039361 | AMEX60DDU001039361 |
| AMEX60DDU001027652 | AMEX60DDU001027652 |
| AMEX60DD012641 | GP1BA[nr] |
| AMEX60DDU001007827 | LOC112543511[nr] |
| AMEX60DDU001008912 | AMEX60DDU001008912 |
| AMEX60DDU001004140 | AMEX60DDU001004140 |
| AMEX60DD041471 | V2R[nr]\|CASR[hs] |
| AMEX60DDU001035839 | AMEX60DDU001035839 |
| AMEX60DD010372 | LOC115468252[nr]\|TRIM39[hs] |
| AMEX60DD044507 | RPL34 |
| AMEX60DD032736 | RPSA[nr]\|RPSAP47[hs] |
| AMEX60DDU001008425 | AMEX60DDU001008425 |
| AMEX60DD037871 | RBMX2 |
| AMEX60DDU001035782 | AMEX60DDU001035782 |
| AMEX60DDU001040414 | ROHU_026156[nr] |
| AMEX60DD036138 | BPNT1 |
| AMEX60DDU001001672 | LOC102444972[nr] |
| AMEX60DD000423 | AMEX60DD000423 |
| AMEX60DD022886 | AMEX60DD022886 |
| AMEX60DDU001001498 | LOC114470090[nr]\|HCG_1642748[hs] |
| AMEX60DD055602 | MTX2 |
| AMEX60DDU001034181 | LOC110523276[nr]\|LOC105373926[hs] |
| AMEX60DDU001037863 | LOC115567150[nr] |
| AMEX60DD035701 | NAPB |
| AMEX60DDU001002532 | AMEX60DDU001002532 |
| AMEX60DDU001022587 | AMEX60DDU001022587 |
| AMEX60DDU001037074 | LOC109070583[nr]\|HARBI1[hs] |
| AMEX60DDU001024885 | AMEX60DDU001024885 |
| AMEX60DDU001031935 | AMEX60DDU001031935 |
| AMEX60DDU001001421 | AMEX60DDU001001421 |
| AMEX60DD039905 | LOC111197639[nr]\|GIN1[hs] |
| AMEX60DDU001029666 | LOC115084588[nr] |
| AMEX60DD041396 | AMEX60DD041396 |
| AMEX60DD031783 | MVB12A |
| AMEX60DDU001003098 | AMEX60DDU001003098 |
| AMEX60DDU001013806 | AMEX60DDU001013806 |
| AMEX60DDU001033918 | LOC115426258[nr]\|HARBI1[hs] |
| AMEX60DDU001010392 | AMEX60DDU001010392 |

| | |
| --- | --- |
| AMEX60DD030242 | LOC115079990[nr]\|PCDHGA5[hs] |
| AMEX60DDU001019135 | AMEX60DDU001019135 |
| AMEX60DD038117 | STK17A |
| AMEX60DDU001033338 | AMEX60DDU001033338 |
| AMEX60DDU001010584 | AMEX60DDU001010584 |
| AMEX60DDU001000705 | DR999_PMT17736[nr]\|ARNTL[hs] |
| AMEX60DDU001006902 | AMEX60DDU001006902 |
| AMEX60DD052495 | CISD1 |
| AMEX60DDU001006943 | EGR3 |
| AMEX60DDU001030480 | AMEX60DDU001030480 |
| AMEX60DDU001033045 | AMEX60DDU001033045 |
| AMEX60DDU001014761 | AMEX60DDU001014761 |
| AMEX60DDU001035389 | AMEX60DDU001035389 |
| AMEX60DD033227 | SLC66A3 |
| AMEX60DD017087 | ANKRD11 |
| AMEX60DD007725 | AMEX60DD007725 |
| AMEX60DD054184 | AMEX60DD054184 |
| AMEX60DD042312 | ARSB |
| AMEX60DD056330 | AMEX60DD056330 |
| AMEX60DDU001003345 | AMEX60DDU001003345 |
| AMEX60DDU001004136 | LOC108698892[nr] |
| AMEX60DD042077 | NDUFS4 |
| AMEX60DD010796 | LOC102461666[nr] |
| AMEX60DDU001038572 | AMEX60DDU001038572 |
| AMEX60DDU001024715 | PARPI_0004082[nr] |
| AMEX60DD023361 | COL7A1 |
| AMEX60DD020948 | LOC102032017[nr]\|HS3ST4[hs] |
| AMEX60DDU001017649 | AMEX60DDU001017649 |
| AMEX60DD014871 | AMEX60DD014871 |
| AMEX60DD018479 | AMEX60DD018479 |
| AMEX60DD018971 | AMEX60DD018971 |
| AMEX60DD022213 | AMEX60DD022213 |
| AMEX60DDU001001061 | AMEX60DDU001001061 |
| AMEX60DDU001012593 | AMEX60DDU001012593 |
| AMEX60DDU001004035 | DPX16_14822[nr] |
| AMEX60DD005329 | LOC115467978[nr]\|PTPMT1[hs] |
| AMEX60DDU001020470 | AMEX60DDU001020470 |
| AMEX60DD020056 | CDC20 |
| AMEX60DD043655 | AMEX60DD043655 |
| AMEX60DD036909 | INPPL1 |
| AMEX60DD013437 | ALOX12[nr] |
| AMEX60DD000857 | D9C73_027807[nr]\|TPST2[hs] |
| AMEX60DDU001002455 | AMEX60DDU001002455 |
| AMEX60DD043310 | VPS13A |
| AMEX60DDU001005203 | AMEX60DDU001005203 |

| | |
| --- | --- |
| AMEX60DDU001019879 | AMEX60DDU001019879 |
| AMEX60DD045651 | N4BP2 |
| AMEX60DD012530 | AMEX60DD012530 |
| AMEX60DD025440 | SMC1A |
| AMEX60DDU001020217 | AMEX60DDU001020217 |
| AMEX60DD037765 | DRP2 |
| AMEX60DDU001007349 | AMEX60DDU001007349 |
| AMEX60DD055886 | ATP5MC2 |
| AMEX60DDU001006350 | AMEX60DDU001006350 |
| AMEX60DDU001004464 | AMEX60DDU001004464 |
| AMEX60DDU001033483 | ORF2[nr] |
| AMEX60DD026665 | AMEX60DD026665 |
| AMEX60DDU001005012 | AMEX60DDU001005012 |
| AMEX60DD044095 | LOC115472519[nr] |
| AMEX60DDU001016602 | AMEX60DDU001016602 |
| AMEX60DDU001004289 | AMEX60DDU001004289 |
| AMEX60DD007683 | AMEX60DD007683 |
| AMEX60DD022417 | LYPA_23C003096[nr]\|PLXDC2[hs] |
| AMEX60DDU001030376 | POL[nr] |
| AMEX60DD053721 | LOC115481940[nr] |
| AMEX60DD035591 | LOC115087006[nr] |
| AMEX60DD003000 | AMEX60DD003000 |
| AMEX60DDU001032825 | AMEX60DDU001032825 |
| AMEX60DDU001028157 | AMEX60DDU001028157 |
| AMEX60DD013489 | AMEX60DD013489 |
| AMEX60DD037388 | AMEX60DD037388 |
| AMEX60DD012386 | AMEX60DD012386 |
| AMEX60DD015622 | TPPP3 |
| AMEX60DDU001037244 | AMEX60DDU001037244 |
| AMEX60DDU001019152 | AMEX60DDU001019152 |
| AMEX60DD022695 | AMEX60DD022695 |
| AMEX60DDU001036634 | AMEX60DDU001036634 |
| AMEX60DDU001030593 | AMEX60DDU001030593 |
| AMEX60DD055579 | WIPF1 |
| AMEX60DD043409 | AMEX60DD043409 |
| AMEX60DD001840 | AMEX60DD001840 |
| AMEX60DD003058 | DIS3L2 |
| AMEX60DD016512 | AMEX60DD016512 |
| AMEX60DD033443 | TMEM14A |
| AMEX60DD014736 | GOLPH3L |
| AMEX60DDU001013606 | AMEX60DDU001013606 |
| AMEX60DD006029 | AMEX60DD006029 |
| AMEX60DDU001032900 | AMEX60DDU001032900 |
| AMEX60DDU001029672 | AMEX60DDU001029672 |
| AMEX60DD018074 | AMEX60DD018074 |

| | |
|---|---|
| AMEX60DD026330 | AMEX60DD026330 |
| AMEX60DD048001 | CCDC138 |
| AMEX60DDU001013795 | AMEX60DDU001013795 |
| AMEX60DDU001033057 | AMEX60DDU001033057 |
| AMEX60DDU001029565 | AMEX60DDU001029565 |
| AMEX60DDU001000973 | AMEX60DDU001000973 |
| AMEX60DD041328 | AMEX60DD041328 |
| AMEX60DD012812 | AMEX60DD012812 |
| AMEX60DD024118 | C4H3ORF18[nr]\|C3ORF18[hs] |
| AMEX60DD012869 | LRCH4[nr]\|LRCH3[hs] |
| AMEX60DD041392 | LOC115079516[nr]\|ACSBG2[hs] |
| AMEX60DDU001030233 | ROHU_019343[nr]\|ENV[hs] |
| AMEX60DD047169 | AMEX60DD047169 |
| AMEX60DD045158 | LOC106702273[nr]\|ENV[hs] |
| AMEX60DD017794 | AMEX60DD017794 |
| AMEX60DD002620 | GIGYF2 |
| AMEX60DDU001003081 | AMEX60DDU001003081 |
| AMEX60DDU001027256 | LOC106706602[nr] |
| AMEX60DDU001021789 | AMEX60DDU001021789 |
| AMEX60DD022904 | AMEX60DD022904 |
| AMEX60DDU001024517 | AMEX60DDU001024517 |
| AMEX60DD007303 | POLD4 |
| AMEX60DDU001004903 | AMEX60DDU001004903 |
| AMEX60DD000402 | N/A |
| AMEX60DDU001001127 | AMEX60DDU001001127 |
| AMEX60DD048922 | TOMM6[nr] |
| AMEX60DD049070 | TPT1[nr] |
| AMEX60DDU001001893 | AMEX60DDU001001893 |
| AMEX60DD056519 | LOC114793592[nr] |
| AMEX60DDU001001070 | CPEB1 |
| AMEX60DDU001022294 | AMEX60DDU001022294 |
| AMEX60DD054852 | RAB34 |
| AMEX60DD041969 | C7 |
| AMEX60DD025514 | FAM120C |
| AMEX60DDU001019489 | AMEX60DDU001019489 |
| AMEX60DD011433 | DLST |
| AMEX60DD020758 | GNG13 |
| AMEX60DDU001002040 | PFDN2[nr] |
| AMEX60DD047672 | AMEX60DD047672 |
| AMEX60DD044356 | FBP1[hs] |
| AMEX60DDU001022565 | AMEX60DDU001022565 |
| AMEX60DDU001030762 | AMEX60DDU001030762 |
| AMEX60DDU001002777 | AMEX60DDU001002777 |
| AMEX60DDU001021464 | AMEX60DDU001021464 |
| AMEX60DD046405 | LOC115461237[nr]\|RNF145[hs] |

| | |
|---|---|
| AMEX60DD013582 | AMEX60DD013582 |
| AMEX60DD043726 | LOC102684371[nr] |
| AMEX60DD017135 | CDT1 |
| AMEX60DD040425 | AMEX60DD040425 |
| AMEX60DDU001003984 | AMEX60DDU001003984 |
| AMEX60DD027689 | LOC115098157[nr]\|SOWAHC[hs] |
| AMEX60DDU001005854 | CCDC88A |
| AMEX60DDU001016431 | POL2[nr] |
| AMEX60DD027581 | LOC113837993[nr] |
| AMEX60DDU001019170 | AMEX60DDU001019170 |
| AMEX60DDU001015460 | XELAEV_18005991MG[nr] |
| AMEX60DD003189 | CLDN1 |
| AMEX60DD021818 | AMEX60DD021818 |
| AMEX60DDU001006522 | LOC112117576[nr] |
| AMEX60DDU001039623 | AMEX60DDU001039623 |
| AMEX60DDU001000567 | AMEX60DDU001000567 |
| AMEX60DD039998 | PMP2[nr] |
| AMEX60DDU001011427 | AMEX60DDU001011427 |
| AMEX60DDU001001300 | AMEX60DDU001001300 |
| AMEX60DDU001041046 | AMEX60DDU001041046 |
| AMEX60DDU001007646 | AMEX60DDU001007646 |
| AMEX60DD044135 | AMEX60DD044135 |
| AMEX60DD046626 | AMEX60DD046626 |
| AMEX60DD034749 | RIN2 |
| AMEX60DD036069 | TATDN3 |
| AMEX60DDU001024573 | LOC112543511[nr] |
| AMEX60DD044598 | AMEX60DD044598 |
| AMEX60DD021821 | LOC106098505[nr] |
| AMEX60DDU001007286 | AMEX60DDU001007286 |
| AMEX60DDU001008980 | L1TD1-LIKE[nr] |
| AMEX60DDU001003504 | AMEX60DDU001003504 |
| AMEX60DDU001026691 | AMEX60DDU001026691 |
| AMEX60DD016282 | LOC115080228[nr]\|SLC6A15[hs] |
| AMEX60DDU001008779 | AMEX60DDU001008779 |
| AMEX60DDU001027681 | AMEX60DDU001027681 |
| AMEX60DDU001007559 | LOC111559200[nr] |
| AMEX60DD023200 | AMEX60DD023200 |
| AMEX60DD023375 | AMEX60DD023375 |
| AMEX60DDU001004104 | AMEX60DDU001004104 |
| AMEX60DDU001041440 | AMEX60DDU001041440 |
| AMEX60DDU001018889 | AMEX60DDU001018889 |
| AMEX60DD028526 | AMEX60DD028526 |
| AMEX60DD013927 | AMEX60DD013927 |
| AMEX60DD013928 | AMEX60DD013928 |
| AMEX60DD023625 | AMEX60DD023625 |

| | |
|---|---|
| AMEX60DD036419 | AMEX60DD036419 |
| AMEX60DDU001007614 | AMEX60DDU001007614 |
| AMEX60DD021183 | AMEX60DD021183 |
| AMEX60DDU001038909 | LOC112547415[nr] |
| AMEX60DD045530 | TMEM165 |
| AMEX60DDU001006905 | AMEX60DDU001006905 |
| AMEX60DDU001038430 | AMEX60DDU001038430 |
| AMEX60DD041591 | DCAF12 |
| AMEX60DD024290 | CCER2[nr]\|CHGA[hs] |
| AMEX60DDU001005929 | LOC115465750[nr]\|RPS27A[hs] |
| AMEX60DD031109 | AMEX60DD031109 |
| AMEX60DDU001034383 | LOC108785065[nr] |
| AMEX60DDU001016033 | AMEX60DDU001016033 |
| AMEX60DDU001013104 | AMEX60DDU001013104 |
| AMEX60DDU001015856 | AMEX60DDU001015856 |
| AMEX60DD013771 | D9C73_028430[nr] |
| AMEX60DD002174 | DR999_PMT11070[nr] |
| AMEX60DDU001026599 | AMEX60DDU001026599 |
| AMEX60DD031843 | RDH8 |
| AMEX60DD056668 | LOC114789815[nr]\|ZNF79[hs] |
| AMEX60DDU001033131 | AMEX60DDU001033131 |
| AMEX60DDU001025501 | AMEX60DDU001025501 |
| AMEX60DD035216 | LOC115087101[nr]\|CRIM1[hs] |
| AMEX60DDU001026546 | AMEX60DDU001026546 |
| AMEX60DD046130 | KRCC1[nr]\|ZMAT4[hs] |
| AMEX60DD008977 | AMEX60DD008977 |
| AMEX60DDU001034846 | AMEX60DDU001034846 |
| AMEX60DD054114 | ACACA[nr] |
| AMEX60DDU001002198 | AMEX60DDU001002198 |
| AMEX60DDU001005796 | AMEX60DDU001005796 |
| AMEX60DD051309 | AMEX60DD051309 |
| AMEX60DD047040 | AMEX60DD047040 |
| AMEX60DD031973 | RAD23A[nr] |
| AMEX60DD005353 | AMEX60DD005353 |
| AMEX60DDU001018881 | LOC115370421[nr] |
| AMEX60DD036473 | YIPF3 |
| AMEX60DDU001013010 | AMEX60DDU001013010 |
| AMEX60DD043217 | NAA35 |
| AMEX60DDU001025613 | LOC106702273[nr] |
| AMEX60DD031087 | AMEX60DD031087 |
| AMEX60DDU001005249 | AMEX60DDU001005249 |
| AMEX60DDU001030325 | LOC112432775[nr] |
| AMEX60DD051715 | AMEX60DD051715 |
| AMEX60DDU001023820 | AMEX60DDU001023820 |
| AMEX60DDU001014599 | AMEX60DDU001014599 |

| | |
|---|---|
| AMEX60DDU001008007 | AMEX60DDU001008007 |
| AMEX60DDU001031333 | AMEX60DDU001031333 |
| AMEX60DD010311 | PGAP3 |
| AMEX60DD032567 | AMEX60DD032567 |
| AMEX60DD027488 | DR999_PMT15446[nr] |
| AMEX60DD001740 | SEC62 |
| AMEX60DD023935 | MDFIC2 |
| AMEX60DDU001023611 | LOC109047699[nr]\|HARBI1[hs] |
| AMEX60DDU001017403 | AMEX60DDU001017403 |
| AMEX60DD028009 | AMEX60DD028009 |
| AMEX60DDU001025120 | AMEX60DDU001025120 |
| AMEX60DDU001020463 | AMEX60DDU001020463 |
| AMEX60DDU001034362 | LOC115082671[nr] |
| AMEX60DD001704 | ACAP2 |
| AMEX60DD054792 | GOSR1 |
| AMEX60DDU001026671 | AMEX60DDU001026671 |
| AMEX60DDU001000961 | AMEX60DDU001000961 |
| AMEX60DDU001005851 | CCDC88A |
| AMEX60DDU001038169 | AMEX60DDU001038169 |
| AMEX60DD018929 | AMEX60DD018929 |
| AMEX60DD044704 | AMEX60DD044704 |
| AMEX60DDU001006823 | MARCKS |
| AMEX60DD028245 | KAT8[nr] |
| AMEX60DDU001028237 | AMEX60DDU001028237 |
| AMEX60DDU001002972 | AMEX60DDU001002972 |
| AMEX60DDU001039047 | LOC112846876[nr] |
| AMEX60DD037482 | CCDC160 |
| AMEX60DD047147 | AMEX60DD047147 |
| AMEX60DDU001015280 | AMEX60DDU001015280 |
| AMEX60DD003004 | LOC112116665[nr]\|CYP2J2[hs] |
| AMEX60DDU001003755 | AMEX60DDU001003755 |
| AMEX60DD051382 | SMIM1 |
| AMEX60DDU001015584 | LOC115381268[nr] |
| AMEX60DDU001011143 | RTL1[hs] |
| AMEX60DDU001002827 | AMEX60DDU001002827 |
| AMEX60DD032070 | CACNA1A |
| AMEX60DDU001009319 | AMEX60DDU001009319 |
| AMEX60DD006176 | RPL11 |
| AMEX60DD000174 | GOLGA3 |
| AMEX60DDU001040953 | AMEX60DDU001040953 |
| AMEX60DDU001016294 | AMEX60DDU001016294 |
| AMEX60DDU001030878 | AMEX60DDU001030878 |
| AMEX60DD026552 | AMEX60DD026552 |
| AMEX60DDU001031735 | AMEX60DDU001031735 |
| AMEX60DD033742 | LOC115894791[nr] |

| | |
|---|---|
| AMEX60DD033743 | LOC115894791[nr] |
| AMEX60DD033744 | LOC115894791[nr] |
| AMEX60DDU001023757 | AREL1[nr] |
| AMEX60DDU001007905 | MEIOB |
| AMEX60DDU001026452 | AMEX60DDU001026452 |
| AMEX60DDU001021018 | AMEX60DDU001021018 |
| AMEX60DDU001040821 | AMEX60DDU001040821 |
| AMEX60DDU001039553 | AMEX60DDU001039553 |
| AMEX60DDU001015778 | AMEX60DDU001015778 |
| AMEX60DD041793 | AMEX60DD041793 |
| AMEX60DD020738 | LOC115076211[nr]\|SSTR2[hs] |
| AMEX60DDU001022833 | AMEX60DDU001022833 |
| AMEX60DDU001000043 | AMEX60DDU001000043 |
| AMEX60DDU001040759 | AMEX60DDU001040759 |
| AMEX60DDU001014378 | AMEX60DDU001014378 |
| AMEX60DD023047 | LOC101350477[nr]\|PRDM9[hs] |
| AMEX60DDU001031372 | AMEX60DDU001031372 |
| AMEX60DD046485 | LOC108802514[nr]\|PRDM9[hs] |
| AMEX60DD010303 | LOC115074161[nr]\|TCAP[hs] |
| AMEX60DDU001036120 | AMEX60DDU001036120 |
| AMEX60DDU001041226 | AMEX60DDU001041226 |
| AMEX60DDU001027840 | AMEX60DDU001027840 |
| AMEX60DD044533 | SEC24B |
| AMEX60DD017342 | KDELR1 |
| AMEX60DD034547 | CCSAP |
| AMEX60DDU001039780 | LOC115084588[nr] |
| AMEX60DD011843 | PRKCH |
| AMEX60DDU001028133 | AMEX60DDU001028133 |
| AMEX60DD050285 | ODF2.L[nr]\|ODF2[hs] |
| AMEX60DDU001027740 | AMEX60DDU001027740 |
| AMEX60DDU001014490 | AMEX60DDU001014490 |
| AMEX60DD051521 | AMEX60DD051521 |
| AMEX60DDU001039915 | AMEX60DDU001039915 |
| AMEX60DDU001034261 | AMEX60DDU001034261 |
| AMEX60DD010544 | LOC102445187[nr] |
| AMEX60DDU001015393 | LOC107571006[nr] |
| AMEX60DDU001004342 | AMEX60DDU001004342 |
| AMEX60DDU001037213 | AMEX60DDU001037213 |
| AMEX60DD028392 | LOC107723699[nr] |
| AMEX60DD040910 | LOC107723699[nr] |
| AMEX60DDU001035748 | D9C73_028124[nr] |
| AMEX60DDU001035143 | LOC112545447[nr] |
| AMEX60DDU001005867 | AMEX60DDU001005867 |
| AMEX60DD000597 | VPS37B |
| AMEX60DD014856 | LOC115639392[nr]\|KRTCAP2[hs] |

| | |
| --- | --- |
| AMEX60DDU001032673 | AMEX60DDU001032673 |
| AMEX60DDU001002691 | AMEX60DDU001002691 |
| AMEX60DD045930 | GRPEL1 |
| AMEX60DD026174 | CDK5[nr] |
| AMEX60DD030113 | LOC108786311[nr]\|SLC7A1[hs] |
| AMEX60DD009968 | PHOSPHO1 |
| AMEX60DD053143 | TECTB |
| AMEX60DD021283 | PLCD1 |
| AMEX60DD035998 | EML4 |
| AMEX60DD009881 | AMEX60DD009881 |
| AMEX60DD032293 | AMEX60DD032293 |
| AMEX60DD022233 | PEX1 |
| AMEX60DDU001024225 | LOC108711333[nr]\|HARBI1[hs] |
| AMEX60DD001857 | SSR3 |
| AMEX60DD003515 | DR999_PMT03532[nr]\|LYSMD4[hs] |
| AMEX60DDU001018323 | LOC112545658[nr] |
| AMEX60DD033273 | AMEX60DD033273 |
| AMEX60DDU001015041 | LOC106733090[nr] |
| AMEX60DDU001035378 | LOC115084588[nr] |
| AMEX60DDU001038890 | AMEX60DDU001038890 |
| AMEX60DDU001012077 | AMEX60DDU001012077 |
| AMEX60DDU001003579 | E1301_TTI003913[nr] |
| AMEX60DDU001023276 | LOC107983588[nr]\|ZNF605[hs] |
| AMEX60DDU001030495 | AMEX60DDU001030495 |
| AMEX60DDU001026741 | AMEX60DDU001026741 |
| AMEX60DDU001000015 | AMEX60DDU001000015 |
| AMEX60DD054822 | DR999_PMT18471[nr]\|MYO18A[hs] |
| AMEX60DD007620 | PAWR |
| AMEX60DD017844 | BBS2[nr] |
| AMEX60DDU001006689 | LOC112543511[nr] |
| AMEX60DDU001024571 | AMEX60DDU001024571 |
| AMEX60DDU001012703 | LOC112547415[nr] |
| AMEX60DD011032 | PPP1R36 |
| AMEX60DDU001017882 | AMEX60DDU001017882 |
| AMEX60DDU001002312 | AMEX60DDU001002312 |
| AMEX60DD054449 | LOC104263286[nr] |
| AMEX60DDU001006387 | AMEX60DDU001006387 |
| AMEX60DDU001026873 | LOC102461666[nr] |
| AMEX60DDU001034637 | LOC106732794[nr] |
| AMEX60DD018550 | SWT1 |
| AMEX60DDU001025173 | AMEX60DDU001025173 |
| AMEX60DD027109 | HELZ2 |
| AMEX60DDU001041712 | AMEX60DDU001041712 |
| AMEX60DD010204 | PNPO |
| AMEX60DD017910 | IRGC |

| | |
| --- | --- |
| AMEX60DDU001019755 | AMEX60DDU001019755 |
| AMEX60DDU001007285 | AMEX60DDU001007285 |
| AMEX60DD029246 | AMEX60DD029246 |
| AMEX60DDU001029613 | AMEX60DDU001029613 |
| AMEX60DD048398 | LOC115092307[nr]\|SLC51A[hs] |
| AMEX60DD030861 | GALK1 |
| AMEX60DDU001026981 | AMEX60DDU001026981 |
| AMEX60DDU001029627 | AMEX60DDU001029627 |
| AMEX60DDU001027355 | AMEX60DDU001027355 |
| AMEX60DD043625 | LOC115094349[nr]\|ZNF418[hs] |
| AMEX60DD016097 | AMEX60DD016097 |
| AMEX60DD019614 | AMEX60DD019614 |
| AMEX60DD029425 | LOC115094349[nr]\|HCG_1782854[hs] |
| AMEX60DDU001011459 | LOC102461666[nr] |
| AMEX60DDU001002698 | LOC106731944[nr] |
| AMEX60DD031295 | AMEX60DD031295 |
| AMEX60DD054839 | LOC106487790[nr]\|FAM222B[hs] |
| AMEX60DDU001008744 | LOC102461666[nr] |
| AMEX60DDU001005831 | LOC112547415[nr] |
| AMEX60DDU001004055 | AMEX60DDU001004055 |
| AMEX60DD047704 | LOC107121315[nr] |
| AMEX60DDU001023678 | AMEX60DDU001023678 |
| AMEX60DDU001016935 | ORF2[nr]\|UNKNOWN[hs] |
| AMEX60DD015280 | LOC115470887[nr] |
| AMEX60DD036076 | MONAX_5E030999[nr]\|RPS6KC1[hs] |
| AMEX60DD005348 | NUP160 |
| AMEX60DDU001023838 | LOC106733090[nr] |
| AMEX60DDU001038120 | LOC105357518[nr] |
| AMEX60DD046050 | SLBP |
| AMEX60DDU001021544 | AMEX60DDU001021544 |
| AMEX60DDU001013174 | LOC111559199[nr] |
| AMEX60DD036609 | PRDM9[nr]\|ZNF432[hs] |
| AMEX60DD002799 | FGF17 |
| AMEX60DD034230 | LOC113071349[nr]\|SNRPN[hs] |
| AMEX60DDU001015688 | AMEX60DDU001015688 |
| AMEX60DD021987 | AMEX60DD021987 |
| AMEX60DD040309 | AMEX60DD040309 |
| AMEX60DD045592 | AMEX60DD045592 |
| AMEX60DD049149 | AMEX60DD049149 |
| AMEX60DDU001038059 | AMEX60DDU001038059 |
| AMEX60DD012350 | LOC114789697[nr]\|ZNF658[hs] |
| AMEX60DD053433 | LOC101522528[nr]\|ZNF268[hs] |
| AMEX60DDU001016896 | LOC102461666[nr] |
| AMEX60DD024269 | LGALS4[nr] |
| AMEX60DDU001027772 | AMEX60DDU001027772 |

| | |
|---|---|
| AMEX60DDU001035303 | AMEX60DDU001035303 |
| AMEX60DD046017 | DPX16_12833[nr] |
| AMEX60DD010121 | AMEX60DD010121 |
| AMEX60DDU001004279 | AMEX60DDU001004279 |
| AMEX60DDU001005776 | AMEX60DDU001005776 |
| AMEX60DDU001010307 | AMEX60DDU001010307 |
| AMEX60DD049579 | AMEX60DD049579 |
| AMEX60DD035062 | AMEX60DD035062 |
| AMEX60DD019329 | LOC104523850[nr] |
| AMEX60DD050476 | AMEX60DD050476 |
| AMEX60DDU001026221 | AMEX60DDU001026221 |
| AMEX60DD015870 | AMEX60DD015870 |
| AMEX60DD046963 | SIDT1 |
| AMEX60DDU001014295 | AMEX60DDU001014295 |
| AMEX60DDU001004482 | LOC115815443[nr] |
| AMEX60DD013621 | MED16 |
| AMEX60DDU001037256 | AMEX60DDU001037256 |
| AMEX60DD031665 | AMEX60DD031665 |
| AMEX60DDU001016045 | LOC112546789[nr] |
| AMEX60DD003516 | ADAMTS17 |
| AMEX60DD011999 | AMEX60DD011999 |
| AMEX60DD012572 | LOC107986982 |
| AMEX60DDU001032463 | LOC115088534[nr]\|HARBI1[hs] |
| AMEX60DD024611 | AMEX60DD024611 |
| AMEX60DDU001031487 | AMEX60DDU001031487 |
| AMEX60DD026040 | LOC115569969[nr] |
| AMEX60DD004560 | LOC112116036[nr]\|IFITM2[hs] |
| AMEX60DDU001028383 | AMEX60DDU001028383 |
| AMEX60DD034457 | AB205_0199010[nr]\|RPS25P6[hs] |
| AMEX60DD043113 | SMARCA2[nr]\|SMARCA4[hs] |
| AMEX60DDU001020524 | AMEX60DDU001020524 |
| AMEX60DD007481 | AMEX60DD007481 |
| AMEX60DDU001009846 | LOC101944505[nr] |
| AMEX60DDU001019876 | AMEX60DDU001019876 |
| AMEX60DD042300 | LOC115374818[nr] |
| AMEX60DD033119 | AMEX60DD033119 |
| AMEX60DDU001002774 | LOC114552212[nr] |
| AMEX60DD013491 | AMEX60DD013491 |
| AMEX60DD013753 | AMEX60DD013753 |
| AMEX60DD022349 | AMEX60DD022349 |
| AMEX60DDU001020759 | AMEX60DDU001020759 |
| AMEX60DDU001003944 | AMEX60DDU001003944 |
| AMEX60DDU001037686 | LOC115075634[nr] |
| AMEX60DD040843 | LOC115647205[nr]\|FBXL6[hs] |
| AMEX60DDU001018568 | AMEX60DDU001018568 |

| | |
| --- | --- |
| AMEX60DD053992 | DR999_PMT15771[nr]\|RBM7[hs] |
| AMEX60DD051662 | LOC108696235[nr]\|SAR1A[hs] |
| AMEX60DDU001037406 | AMEX60DDU001037406 |
| AMEX60DDU001025606 | AMEX60DDU001025606 |
| AMEX60DDU001020391 | AMEX60DDU001020391 |
| AMEX60DD025253 | RASGRP2 |
| AMEX60DDU001006478 | AMEX60DDU001006478 |
| AMEX60DD038942 | LOC108705671[nr] |
| AMEX60DD033189 | LRATD1 |
| AMEX60DDU001001857 | RBIS |
| AMEX60DD050925 | AB205_0125540[nr]\|FCN1[hs] |
| AMEX60DDU001024902 | UY3_10192[nr] |
| AMEX60DDU001018628 | AMEX60DDU001018628 |
| AMEX60DDU001015478 | AMEX60DDU001015478 |
| AMEX60DD035280 | ZBTB18 |
| AMEX60DDU001016303 | AMEX60DDU001016303 |
| AMEX60DD047522 | LOC108698892[nr]\|NYNRIN[hs] |
| AMEX60DD043899 | UAP1L1 |
| AMEX60DDU001038444 | AMEX60DDU001038444 |
| AMEX60DD006414 | TM7SF3 |
| AMEX60DDU001012362 | AMEX60DDU001012362 |
| AMEX60DDU001007315 | AMEX60DDU001007315 |
| AMEX60DDU001008193 | LOC102461666[nr] |
| AMEX60DDU001015971 | LOC114015372[nr]\|SZT2[hs] |
| AMEX60DD009590 | AMEX60DD009590 |
| AMEX60DDU001016405 | AMEX60DDU001016405 |
| AMEX60DDU001001473 | LOC109085450[nr]\|NYNRIN[hs] |
| AMEX60DDU001010767 | AMEX60DDU001010767 |
| AMEX60DDU001036795 | AMEX60DDU001036795 |
| AMEX60DDU001003356 | AMEX60DDU001003356 |
| AMEX60DDU001007022 | AMEX60DDU001007022 |
| AMEX60DDU001004824 | AMEX60DDU001004824 |
| AMEX60DDU001037012 | UY3_09865[nr] |
| AMEX60DD018786 | PLPPR4 |
| AMEX60DDU001005028 | AMEX60DDU001005028 |
| AMEX60DDU001040695 | AMEX60DDU001040695 |
| AMEX60DD018384 | SLC44A3 |
| AMEX60DDU001015490 | LOC115088534[nr] |
| AMEX60DD019751 | LOC102462718[nr]\|KCNC1[hs] |
| AMEX60DDU001017098 | AMEX60DDU001017098 |
| AMEX60DDU001004052 | AMEX60DDU001004052 |
| AMEX60DDU001009957 | AMEX60DDU001009957 |
| AMEX60DD006858 | LOC104522850[nr]\|DENND5B[hs] |
| AMEX60DDU001037339 | AMEX60DDU001037339 |
| AMEX60DDU001000640 | AMEX60DDU001000640 |

| | |
|---|---|
| AMEX60DDU001003048 | AMEX60DDU001003048 |
| AMEX60DDU001037327 | AMEX60DDU001037327 |
| AMEX60DDU001019425 | LOC115383145[nr] |
| AMEX60DDU001029664 | UY3_18610[nr] |
| AMEX60DDU001016136 | AMEX60DDU001016136 |
| AMEX60DDU001005518 | AMEX60DDU001005518 |
| AMEX60DDU001038882 | LOC103060764[nr]\|ZNF268[hs] |
| AMEX60DDU001031174 | AMEX60DDU001031174 |
| AMEX60DD026804 | P3H3 |
| AMEX60DDU001011099 | AMEX60DDU001011099 |
| AMEX60DDU001040838 | AMEX60DDU001040838 |
| AMEX60DDU001009067 | ROHU_014185[nr] |
| AMEX60DD006496 | XELAEV_18016697MG[nr]\|YARS2[hs] |
| AMEX60DD030905 | AMEX60DD030905 |
| AMEX60DDU001037839 | AMEX60DDU001037839 |
| AMEX60DD047765 | NIPA2 |
| AMEX60DDU001004506 | AMEX60DDU001004506 |
| AMEX60DD052161 | AP3M1 |
| AMEX60DDU001017940 | N/A |
| AMEX60DD008031 | AMEX60DD008031 |
| AMEX60DD050223 | AMEX60DD050223 |
| AMEX60DDU001031696 | AMEX60DDU001031696 |
| AMEX60DDU001015642 | AMEX60DDU001015642 |
| AMEX60DDU001001278 | AMEX60DDU001001278 |
| AMEX60DD023558 | LOC104339568[nr] |
| AMEX60DD022490 | DR999_PMT07233[nr]\|VWDE[hs] |
| AMEX60DDU001005428 | AMEX60DDU001005428 |
| AMEX60DDU001008718 | LOC101944505[nr] |
| AMEX60DD041351 | GGT6[nr]\|GGT1[hs] |
| AMEX60DD002853 | AMEX60DD002853 |
| AMEX60DDU001002745 | LOC112545447[nr] |
| AMEX60DD019557 | YIPF1 |
| AMEX60DD027452 | UBE2V1 |
| AMEX60DDU001004105 | GSONMT00055939001[nr] |
| AMEX60DDU001036932 | AMEX60DDU001036932 |
| AMEX60DD005639 | ARID1A[nr] |
| AMEX60DD019253 | AMEX60DD019253 |
| AMEX60DD040981 | AMEX60DD040981 |
| AMEX60DD042814 | AMEX60DD042814 |
| AMEX60DDU001023616 | LOC106702273[nr]\|ENV[hs] |
| AMEX60DD037217 | AMEX60DD037217 |
| AMEX60DDU001041706 | AMEX60DDU001041706 |
| AMEX60DDU001027950 | AMEX60DDU001027950 |
| AMEX60DDU001030383 | LOC112844208[nr] |
| AMEX60DD055343 | ADPRH |

| | |
|---|---|
| AMEX60DD022547 | LOC115094431[nr] |
| AMEX60DD000832 | CRYBB3 |
| AMEX60DD044375 | LOC103480842[nr] |
| AMEX60DD046882 | LRFN4B[nr]\|RTL1[hs] |
| AMEX60DD023180 | LOC101522528[nr]\|ZNF268[hs] |
| AMEX60DD029857 | LOC115466757[nr]\|COX14[hs] |
| AMEX60DD053278 | WDR11 |
| AMEX60DD035577 | ZBTB2 |
| AMEX60DDU001035048 | LOC115084588[nr] |
| AMEX60DDU001016952 | AMEX60DDU001016952 |
| AMEX60DD046142 | EIF2AK3 |
| AMEX60DDU001000643 | AMEX60DDU001000643 |
| AMEX60DDU001015849 | LOC102934264[nr] |
| AMEX60DDU001027903 | AMEX60DDU001027903 |
| AMEX60DDU001010264 | AMEX60DDU001010264 |
| AMEX60DDU001037503 | LOC111946802[nr] |
| AMEX60DDU001030128 | AMEX60DDU001030128 |
| AMEX60DD027568 | LOC115401458[nr] |
| AMEX60DD024456 | EXOSC5 |
| AMEX60DDU001041866 | LOC102461666[nr] |
| AMEX60DDU001018040 | AMEX60DDU001018040 |
| AMEX60DD011816 | VCPKMT |
| AMEX60DDU001012693 | AMEX60DDU001012693 |
| AMEX60DDU001019678 | ROHU_019343[nr] |
| AMEX60DDU001031229 | AMEX60DDU001031229 |
| AMEX60DD037146 | PSMD10[nr] |
| AMEX60DDU001034339 | LOC112543511[nr] |
| AMEX60DD055510 | TRAF3IP1 |
| AMEX60DDU001037953 | AMEX60DDU001037953 |
| AMEX60DDU001005565 | LOC115134013[nr] |
| AMEX60DD036179 | CAPN8 |
| AMEX60DDU001008247 | LOC101350216[nr]\|ZNF84[hs] |
| AMEX60DD055965 | GLT8D1 |
| AMEX60DDU001000286 | AMEX60DDU001000286 |
| AMEX60DDU001013499 | AMEX60DDU001013499 |
| AMEX60DD002997 | AMEX60DD002997 |
| AMEX60DD052230 | ZMIZ1 |
| AMEX60DD047948 | LOC106702273[nr]\|ENV[hs] |
| AMEX60DDU001007846 | AMEX60DDU001007846 |
| AMEX60DD001233 | AMEX60DD001233 |
| AMEX60DDU001009188 | LOC115572203[nr] |
| AMEX60DDU001033818 | AMEX60DDU001033818 |
| AMEX60DD020741 | AMEX60DD020741 |
| AMEX60DD032612 | AMEX60DD032612 |
| AMEX60DDU001018216 | AMEX60DDU001018216 |

| | |
|---|---|
| AMEX60DD002830 | AMEX60DD002830 |
| AMEX60DDU001023418 | HCG_1642748[hs] |
| AMEX60DD011147 | ACYP1[nr] |
| AMEX60DD056636 | AMEX60DD056636 |
| AMEX60DD011521 | DISP2 |
| AMEX60DDU001042181 | LOC115478996[nr] |
| AMEX60DDU001008289 | LOC112545447[nr] |
| AMEX60DDU001031128 | AMEX60DDU001031128 |
| AMEX60DDU001026641 | AMEX60DDU001026641 |
| AMEX60DDU001006576 | LOC102354552[nr] |
| AMEX60DDU001007442 | LOC104951079[nr] |
| AMEX60DD040215 | ANKRD46 |
| AMEX60DDU001010071 | AMEX60DDU001010071 |
| AMEX60DD026293 | AMEX60DD026293 |
| AMEX60DD017863 | LOC115476786[nr]\|FPR3[hs] |
| AMEX60DD008733 | AMEX60DD008733 |
| AMEX60DD052625 | MYOF |
| AMEX60DDU001000079 | AMEX60DDU001000079 |
| AMEX60DDU001028337 | LOC115458815[nr]\|POL[hs] |
| AMEX60DD015824 | AMEX60DD015824 |
| AMEX60DD037254 | AMEX60DD037254 |
| AMEX60DDU001026491 | AMEX60DDU001026491 |
| AMEX60DDU001024929 | AMEX60DDU001024929 |
| AMEX60DD009260 | SLC12A6 |
| AMEX60DD009341 | OXA1L |
| AMEX60DD047566 | SHISA5[nr] |
| AMEX60DD047034 | MPZL1 |
| AMEX60DDU001020330 | AMEX60DDU001020330 |
| AMEX60DDU001016060 | AMEX60DDU001016060 |
| AMEX60DDU001013600 | AMEX60DDU001013600 |
| AMEX60DDU001024884 | AMEX60DDU001024884 |
| AMEX60DDU001036952 | AMEX60DDU001036952 |
| AMEX60DDU001021179 | AMEX60DDU001021179 |
| AMEX60DD012770 | AMEX60DD012770 |
| AMEX60DD012071 | CDAN1 |
| AMEX60DD025372 | TAF6L |
| AMEX60DDU001035407 | AMEX60DDU001035407 |
| AMEX60DDU001039687 | AMEX60DDU001039687 |
| AMEX60DDU001012399 | AMEX60DDU001012399 |
| AMEX60DDU001013880 | ROHU_034995[nr]\|H3-3A[hs] |
| AMEX60DD054813 | GIT1[nr]\|GIT2[hs] |
| AMEX60DD023395 | AMEX60DD023395 |
| AMEX60DDU001022709 | AMEX60DDU001022709 |
| AMEX60DD003337 | HDDC3[nr] |
| AMEX60DDU001010202 | AMEX60DDU001010202 |

| | |
| --- | --- |
| AMEX60DDU001014553 | AMEX60DDU001014553 |
| AMEX60DDU001000247 | LOC115361035[nr] |
| AMEX60DDU001022843 | AMEX60DDU001022843 |
| AMEX60DD029339 | DDX23 |
| AMEX60DD010236 | GSONMT00027580001[nr] |
| AMEX60DD012470 | LOC115458147[nr]\|ZNF684[hs] |
| AMEX60DDU001007564 | AMEX60DDU001007564 |
| AMEX60DD004099 | AMEX60DD004099 |
| AMEX60DD041221 | AMEX60DD041221 |
| AMEX60DDU001027378 | AMEX60DDU001027378 |
| AMEX60DD030071 | GALNT10 |
| AMEX60DD047486 | ROBO2[nr] |
| AMEX60DD016622 | GPT2 |
| AMEX60DDU001024063 | AMEX60DDU001024063 |
| AMEX60DD012528 | SPEN |
| AMEX60DD035968 | THADA[nr] |
| AMEX60DDU001029519 | AMEX60DDU001029519 |
| AMEX60DD035655 | COMMD1 |
| AMEX60DD022871 | LOC104307617[nr]\|CYCS[hs] |
| AMEX60DD039069 | FHOD3 |
| AMEX60DD007332 | CLDND1 |
| AMEX60DDU001005152 | AMEX60DDU001005152 |
| AMEX60DD038611 | AMEX60DD038611 |
| AMEX60DD013200 | AMEX60DD013200 |
| AMEX60DDU001000195 | LOC108792107[nr]\|CPT1A[hs] |
| AMEX60DDU001000901 | AMEX60DDU001000901 |
| AMEX60DD010330 | MED24 |
| AMEX60DD055237 | LOC107382384[nr]\|TOMM20[hs] |
| AMEX60DDU001020819 | AMEX60DDU001020819 |
| AMEX60DDU001029999 | LOC111190061[nr] |
| AMEX60DD049367 | ZMYM2 |
| AMEX60DD012413 | LOC114803231[nr]\|ZNF79[hs] |
| AMEX60DD011859 | PPM1A |
| AMEX60DDU001000833 | ROHU_010521[nr] |
| AMEX60DDU001040216 | AMEX60DDU001040216 |
| AMEX60DD011061 | AMEX60DD011061 |
| AMEX60DD047455 | LOC106494973[nr]\|C21ORF91[hs] |
| AMEX60DDU001031130 | AMEX60DDU001031130 |
| AMEX60DDU001032004 | UY3_15155[nr] |
| AMEX60DD056625 | AMEX60DD056625 |
| AMEX60DD013909 | LOC115821825[nr] |
| AMEX60DDU001002609 | AMEX60DDU001002609 |
| AMEX60DD042285 | PARPI_0022122[nr]\|HCG_1642748[hs] |
| AMEX60DD022734 | ANO10 |
| AMEX60DD046781 | AMEX60DD046781 |

| | |
|---|---|
| AMEX60DD001593 | AMEX60DD001593 |
| AMEX60DDU001020994 | AMEX60DDU001020994 |
| AMEX60DD025640 | FAM50A |
| AMEX60DD038787 | AMEX60DD038787 |
| AMEX60DDU001038501 | AMEX60DDU001038501 |
| AMEX60DDU001027039 | AMEX60DDU001027039 |
| AMEX60DD053854 | ABCG4 |
| AMEX60DDU001009051 | AMEX60DDU001009051 |
| AMEX60DD032016 | YIPF2[nr]\|YIPF1[hs] |
| AMEX60DD026601 | AMEX60DD026601 |
| AMEX60DDU001011418 | AMEX60DDU001011418 |
| AMEX60DDU001038785 | LOC114772546[nr] |
| AMEX60DDU001023009 | AMEX60DDU001023009 |
| AMEX60DDU001013506 | AMEX60DDU001013506 |
| AMEX60DDU001018906 | LOC108797154[nr] |
| AMEX60DD006458 | PRR5 |
| AMEX60DDU001013725 | AMEX60DDU001013725 |
| AMEX60DD002896 | AMEX60DD002896 |
| AMEX60DDU001032258 | LOC115077698[nr] |
| AMEX60DDU001041916 | AMEX60DDU001041916 |
| AMEX60DD003529 | AMEX60DD003529 |
| AMEX60DDU001039393 | AMEX60DDU001039393 |
| AMEX60DDU001023213 | AMEX60DDU001023213 |
| AMEX60DDU001013202 | LOC115395558[nr] |
| AMEX60DD002487 | LOC105357518[nr] |
| AMEX60DDU001010414 | LOC102461666[nr] |
| AMEX60DD050655 | TMEM250 |
| AMEX60DDU001029886 | E1301_TTI023775[nr] |
| AMEX60DDU001038913 | AMEX60DDU001038913 |
| AMEX60DDU001009637 | AMEX60DDU001009637 |
| AMEX60DD046252 | TEX261 |
| AMEX60DD054010 | AMEX60DD054010 |
| AMEX60DD028783 | AMEX60DD028783 |
| AMEX60DDU001003050 | LOC115384260[nr] |
| AMEX60DD029331 | LOC106702273[nr]\|LOC105377641[hs] |
| AMEX60DDU001035145 | LOC112544000[nr] |
| AMEX60DD037771 | BTK |
| AMEX60DDU001010611 | LOC113746826[nr] |
| AMEX60DDU001006287 | AMEX60DDU001006287 |
| AMEX60DDU001017074 | AMEX60DDU001017074 |
| AMEX60DDU001032438 | AMEX60DDU001032438 |
| AMEX60DD014063 | AMEX60DD014063 |
| AMEX60DD048492 | LOC104080514[nr]\|CNKSR2[hs] |
| AMEX60DD001592 | AMEX60DD001592 |
| AMEX60DD027984 | D9C73_002452[nr]\|DCTPP1[hs] |

| | |
|---|---|
| AMEX60DDU001004537 | LOC115087006[nr] |
| AMEX60DD031927 | LOC111218003[nr]\|PRDX2[hs] |
| AMEX60DDU001001653 | AMEX60DDU001001653 |
| AMEX60DDU001007204 | AMEX60DDU001007204 |
| AMEX60DDU001035063 | AMEX60DDU001035063 |
| AMEX60DDU001014692 | AMEX60DDU001014692 |
| AMEX60DDU001033745 | LOC115388170[nr] |
| AMEX60DDU001023974 | AMEX60DDU001023974 |
| AMEX60DDU001013201 | AMEX60DDU001013201 |
| AMEX60DDU001023163 | LOC108713520[nr] |
| AMEX60DDU001036870 | AMEX60DDU001036870 |
| AMEX60DD027782 | LOC115395558[nr] |
| AMEX60DDU001019504 | AMEX60DDU001019504 |
| AMEX60DD049155 | COG6[nr] |
| AMEX60DD056742 | LOC114789635[nr]\|ZNF420[hs] |
| AMEX60DD017852 | HERPUD1 |
| AMEX60DDU001016744 | AMEX60DDU001016744 |
| AMEX60DDU001008670 | POL[nr]\|RTL1[hs] |
| AMEX60DDU001031115 | LOC102461666[nr] |
| AMEX60DDU001009889 | AMEX60DDU001009889 |
| AMEX60DD046171 | AMEX60DD046171 |
| AMEX60DD019106 | LOC115077848[nr]\|ACAA2[hs] |
| AMEX60DD023521 | AMEX60DD023521 |
| AMEX60DDU001000357 | AMEX60DDU001000357 |
| AMEX60DD031060 | AMEX60DD031060 |
| AMEX60DD040084 | OTUD6B |
| AMEX60DDU001038964 | AMEX60DDU001038964 |
| AMEX60DD027160 | TRIB3[nr]\|TRIB2[hs] |
| AMEX60DDU001014272 | AMEX60DDU001014272 |
| AMEX60DDU001001791 | AMEX60DDU001001791 |
| AMEX60DDU001024039 | AMEX60DDU001024039 |
| AMEX60DDU001039869 | PARPI_0021354[nr] |
| AMEX60DDU001010473 | EIF2B2[nr] |
| AMEX60DDU001018977 | AMEX60DDU001018977 |
| AMEX60DDU001042238 | AMEX60DDU001042238 |
| AMEX60DDU001013817 | AMEX60DDU001013817 |
| AMEX60DD037801 | RBM41 |
| AMEX60DD030097 | ATOX1 |
| AMEX60DD047845 | RPL31 |
| AMEX60DD008734 | LOC115074124[nr]\|UQCC2[hs] |
| AMEX60DDU001002565 | AMEX60DDU001002565 |
| AMEX60DD003367 | CKMT1A[nr]\|CKMT1B[hs] |
| AMEX60DDU001017641 | LOC112547415[nr] |
| AMEX60DDU001019452 | AMEX60DDU001019452 |
| AMEX60DD014900 | MSMP |

| | |
|---|---|
| AMEX60DDU001033152 | AMEX60DDU001033152 |
| AMEX60DDU001014550 | AMEX60DDU001014550 |
| AMEX60DD037240 | AB205_0021700[nr]\|NKRF[hs] |
| AMEX60DDU001004199 | AMEX60DDU001004199 |
| AMEX60DD024092 | PARP3[nr] |
| AMEX60DDU001019221 | FPGS |
| AMEX60DD020923 | AMEX60DD020923 |
| AMEX60DDU001006314 | AMEX60DDU001006314 |
| AMEX60DDU001027630 | LOC116223618[nr] |
| AMEX60DDU001016018 | AMEX60DDU001016018 |
| AMEX60DDU001011513 | AMEX60DDU001011513 |
| AMEX60DD007843 | SLC25A3 |
| AMEX60DDU001007493 | AMEX60DDU001007493 |
| AMEX60DD041732 | D4764_20G0006520[nr]\|C18ORF32[hs] |
| AMEX60DD050112 | AMEX60DD050112 |
| AMEX60DD033180 | AMEX60DD033180 |
| AMEX60DD027155 | TCF15 |
| AMEX60DDU001011912 | AMEX60DDU001011912 |
| AMEX60DD009784 | BECN1 |
| AMEX60DD016783 | SMG5 |
| AMEX60DD014489 | AMEX60DD014489 |
| AMEX60DDU001035562 | AMEX60DDU001035562 |
| AMEX60DDU001038050 | AMEX60DDU001038050 |
| AMEX60DDU001013458 | AMEX60DDU001013458 |
| AMEX60DD055219 | TMEFF2 |
| AMEX60DD051522 | E1301_TTI003913[nr] |
| AMEX60DD017796 | AMEX60DD017796 |
| AMEX60DD033789 | LOC103800072[nr]\|SYNCRIP[hs] |
| AMEX60DDU001006372 | AMEX60DDU001006372 |
| AMEX60DDU001004262 | RHBDF2[nr] |
| AMEX60DD036842 | SNX12 |
| AMEX60DDU001030305 | AMEX60DDU001030305 |
| AMEX60DD002184 | AB205_0023860[nr] |
| AMEX60DDU001023040 | AMEX60DDU001023040 |
| AMEX60DD033365 | AMEX60DD033365 |
| AMEX60DDU001006463 | AMEX60DDU001006463 |
| AMEX60DDU001010574 | AMEX60DDU001010574 |
| AMEX60DD056050 | DTX3L |
| AMEX60DD052072 | LOC115076503[nr]\|C1QA[hs] |
| AMEX60DD029946 | SARNP |
| AMEX60DD046474 | C1H2ORF81[nr]\|C2ORF81[hs] |
| AMEX60DDU001011267 | AMEX60DDU001011267 |
| AMEX60DD007407 | ING3 |
| AMEX60DDU001025564 | AMEX60DDU001025564 |
| AMEX60DD009957 | AMEX60DD009957 |

| | |
|---|---|
| AMEX60DDU001005204 | LOC112217899[nr]\|LOC105373926[hs] |
| AMEX60DDU001013719 | AMEX60DDU001013719 |
| AMEX60DD020398 | LOC115075968[nr] |
| AMEX60DDU001009436 | LOC113431048[nr] |
| AMEX60DD039019 | TEX10 |
| AMEX60DDU001021500 | LOC102461666[nr] |
| AMEX60DDU001025780 | AMEX60DDU001025780 |
| AMEX60DDU001007613 | PARPI_0025466[nr] |
| AMEX60DD010712 | LOC114022023[nr] |
| AMEX60DD039916 | UBE2W |
| AMEX60DDU001041680 | LOC115381268[nr] |
| AMEX60DD020621 | IQCK |
| AMEX60DDU001012261 | AMEX60DDU001012261 |
| AMEX60DDU001037192 | AMEX60DDU001037192 |
| AMEX60DD020914 | XELAEV_18029838MG[nr] |
| AMEX60DD034566 | LOC116220369[nr] |
| AMEX60DDU001005227 | LOC112545447[nr] |
| AMEX60DDU001034101 | AMEX60DDU001034101 |
| AMEX60DDU001008182 | DOT1L |
| AMEX60DDU001003599 | LOC112543511[nr] |
| AMEX60DD022453 | AMEX60DD022453 |
| AMEX60DD022625 | CAPN7 |
| AMEX60DDU001037531 | LOC102461666[nr] |
| AMEX60DD050761 | LOC115097565[nr]\|ZBTB6[hs] |
| AMEX60DDU001023957 | AMEX60DDU001023957 |
| AMEX60DD053000 | RPL39[nr]\|RPL39P5[hs] |
| AMEX60DDU001022606 | AMEX60DDU001022606 |
| AMEX60DDU001028482 | AMEX60DDU001028482 |
| AMEX60DD044770 | C8H4ORF33[nr]\|C4ORF33[hs] |
| AMEX60DDU001041966 | AMEX60DDU001041966 |
| AMEX60DD001373 | AMEX60DD001373 |
| AMEX60DDU001005395 | AMEX60DDU001005395 |
| AMEX60DDU001011283 | LOC112547415[nr] |
| AMEX60DDU001019913 | LOC103567279[nr]\|CEP112[hs] |
| AMEX60DD001235 | CNNM4 |
| AMEX60DD009229 | GSTM2[hs] |
| AMEX60DD035163 | GTF2H5 |
| AMEX60DD025417 | ZBTB3[nr] |
| AMEX60DD007779 | RAB21 |
| AMEX60DD035091 | LOC111565595[nr] |
| AMEX60DDU001025737 | AMEX60DDU001025737 |
| AMEX60DDU001002122 | AMEX60DDU001002122 |
| AMEX60DD012484 | AMEX60DD012484 |
| AMEX60DDU001021579 | AMEX60DDU001021579 |
| AMEX60DDU001009008 | LOC115100255[nr] |

| | |
| --- | --- |
| AMEX60DD003209 | CCDC50 |
| AMEX60DD030987 | CACNA1G |
| AMEX60DD054921 | RPA1.S[nr]\|RPA1[hs] |
| AMEX60DD049680 | FAM181B |
| AMEX60DD017469 | CIBAR2 |
| AMEX60DD031308 | LOC115084588[nr] |
| AMEX60DD010205 | LOC115481498[nr] |
| AMEX60DDU001003412 | AMEX60DDU001003412 |
| AMEX60DD031646 | EPHX3[nr]\|EPHX4[hs] |
| AMEX60DDU001024400 | AMEX60DDU001024400 |
| AMEX60DD035643 | OTX1 |
| AMEX60DDU001015483 | AMEX60DDU001015483 |
| AMEX60DD037983 | GOLGA4 |
| AMEX60DD032298 | PIGQ |
| AMEX60DD053855 | AMEX60DD053855 |
| AMEX60DD020742 | AMEX60DD020742 |
| AMEX60DD028612 | AMEX60DD028612 |
| AMEX60DDU001039956 | AMEX60DDU001039956 |
| AMEX60DDU001009289 | AMEX60DDU001009289 |
| AMEX60DDU001029562 | AMEX60DDU001029562 |
| AMEX60DD046583 | AMEX60DD046583 |
| AMEX60DD020935 | COG7 |
| AMEX60DDU001000006 | PARPI_0031703[nr] |
| AMEX60DDU001037979 | AMEX60DDU001037979 |
| AMEX60DD009764 | NSF[hs] |
| AMEX60DD035398 | BCL11A |
| AMEX60DD000705 | HECTD4[nr] |
| AMEX60DD050762 | AMEX60DD050762 |
| AMEX60DDU001018929 | AMEX60DDU001018929 |
| AMEX60DD010931 | AMEX60DD010931 |
| AMEX60DD022274 | BET1[nr] |
| AMEX60DD031183 | MONAX_5E003019[nr]\|ARSG[hs] |
| AMEX60DD023214 | SETD5 |
| AMEX60DD040757 | AMEX60DD040757 |
| AMEX60DD028456 | CBFA2T2 |
| AMEX60DDU001006385 | AMEX60DDU001006385 |
| AMEX60DDU001029441 | AMEX60DDU001029441 |
| AMEX60DDU001022601 | AMEX60DDU001022601 |
| AMEX60DD051368 | ARHGEF16 |
| AMEX60DDU001003857 | PARPI_0025344[nr] |
| AMEX60DDU001002005 | DEDD |
| AMEX60DDU001040474 | GSONMT00047382001[nr]\|LOC340211[hs] |
| AMEX60DDU001014181 | AMEX60DDU001014181 |
| AMEX60DD005369 | AMEX60DD005369 |
| AMEX60DD031416 | LGALS3BP |

| | |
|---|---|
| AMEX60DDU001000670 | AMEX60DDU001000670 |
| AMEX60DD007948 | GCC1 |
| AMEX60DD033469 | DR999_PMT10442[nr]\|MLIP[hs] |
| AMEX60DD039497 | AMEX60DD039497 |
| AMEX60DDU001023814 | AMEX60DDU001023814 |
| AMEX60DD051776 | AMEX60DD051776 |
| AMEX60DDU001014100 | AMEX60DDU001014100 |
| AMEX60DDU001016780 | LOC112545658[nr] |
| AMEX60DDU001011307 | AMEX60DDU001011307 |
| AMEX60DDU001000747 | AMEX60DDU001000747 |
| AMEX60DD011110 | CINP |
| AMEX60DD047275 | CRYZL1[nr] |
| AMEX60DD019855 | ERI3 |
| AMEX60DDU001016354 | LOC112543511[nr] |
| AMEX60DDU001010814 | AMEX60DDU001010814 |
| AMEX60DDU001025153 | AMEX60DDU001025153 |
| AMEX60DD004376 | LOC112544205[nr] |
| AMEX60DDU001033997 | AMEX60DDU001033997 |
| AMEX60DD022335 | COL28A1[nr] |
| AMEX60DD030776 | SRSF2[nr] |
| AMEX60DDU001025559 | AMEX60DDU001025559 |
| AMEX60DDU001015420 | LOC115572840[nr] |
| AMEX60DDU001033429 | AMEX60DDU001033429 |
| AMEX60DD056778 | LOC112842973[nr] |
| AMEX60DD011963 | CFDP1 |
| AMEX60DD025299 | MACROD1 |
| AMEX60DDU001028328 | AMEX60DDU001028328 |
| AMEX60DDU001031553 | AMEX60DDU001031553 |
| AMEX60DD028291 | BCL7C[nr]\|BCL7B[hs] |
| AMEX60DD020700 | AMEX60DD020700 |
| AMEX60DD000924 | AMEX60DD000924 |
| AMEX60DD004317 | IGHMBP2 |
| AMEX60DD020330 | C14H16ORF71[nr]\|C16ORF71[hs] |
| AMEX60DD008304 | MON2 |
| AMEX60DDU001018822 | AMEX60DDU001018822 |
| AMEX60DD023788 | ATXN7 |
| AMEX60DDU001040426 | AMEX60DDU001040426 |
| AMEX60DD000368 | AMEX60DD000368 |
| AMEX60DD054397 | AMEX60DD054397 |
| AMEX60DDU001003165 | AMEX60DDU001003165 |
| AMEX60DDU001002339 | ORF2P[nr] |
| AMEX60DD035161 | SYNJ2 |
| AMEX60DDU001010613 | AMEX60DDU001010613 |
| AMEX60DD015314 | XELAEV_18000510MG[nr] |
| AMEX60DD047669 | AMEX60DD047669 |

| | |
|---|---|
| AMEX60DD049282 | FLT1 |
| AMEX60DDU001002906 | AMEX60DDU001002906 |
| AMEX60DD009177 | AMEX60DD009177 |
| AMEX60DDU001002922 | ORF2P[nr] |
| AMEX60DDU001026514 | LOC114595149[nr] |
| AMEX60DDU001022930 | DPX16_3403[nr] |
| AMEX60DD055277 | AMEX60DD055277 |
| AMEX60DDU001031299 | AMEX60DDU001031299 |
| AMEX60DD030050 | TIMD4[nr] |
| AMEX60DDU001003906 | AMEX60DDU001003906 |
| AMEX60DDU001013569 | AMEX60DDU001013569 |
| AMEX60DD020353 | LOC104036796[nr]\|PIGQ[hs] |
| AMEX60DD009846 | PLCD3 |
| AMEX60DDU001025074 | AMEX60DDU001025074 |
| AMEX60DDU001019460 | AMEX60DDU001019460 |
| AMEX60DD053570 | AMEX60DD053570 |
| AMEX60DD052812 | AMEX60DD052812 |
| AMEX60DDU001021150 | AMEX60DDU001021150 |
| AMEX60DD031934 | MAST1 |
| AMEX60DDU001001286 | AMEX60DDU001001286 |
| AMEX60DDU001031814 | AMEX60DDU001031814 |
| AMEX60DDU001011770 | D4764_20G0008310[nr] |
| AMEX60DDU001036164 | AMEX60DDU001036164 |
| AMEX60DDU001030460 | AMEX60DDU001030460 |
| AMEX60DDU001041168 | AMEX60DDU001041168 |
| AMEX60DDU001036142 | LOC115084223[nr] |
| AMEX60DDU001036171 | AMEX60DDU001036171 |
| AMEX60DDU001032500 | LOC107385925[nr] |
| AMEX60DDU001032628 | AMEX60DDU001032628 |
| AMEX60DD004408 | DEAF1 |
| AMEX60DD002915 | HK2 |
| AMEX60DDU001039866 | AMEX60DDU001039866 |
| AMEX60DD022137 | AMEX60DD022137 |
| AMEX60DD014633 | AMEX60DD014633 |
| AMEX60DD036487 | EOD39_6952[nr] |
| AMEX60DDU001013109 | AMEX60DDU001013109 |
| AMEX60DD009912 | HROB |
| AMEX60DDU001005809 | AMEX60DDU001005809 |
| AMEX60DD006666 | LMO3 |
| AMEX60DD036491 | GTPBP2 |
| AMEX60DD009795 | LOC115481417[nr]\|AOC3[hs] |
| AMEX60DDU001025670 | LOC112543511[nr] |
| AMEX60DDU001026526 | AMEX60DDU001026526 |
| AMEX60DD037921 | AMEX60DD037921 |
| AMEX60DD009553 | LOC101079486[nr] |

| | |
|---|---|
| AMEX60DD032275 | LOC115080644[nr]\|ZNF175[hs] |
| AMEX60DDU001033433 | AMEX60DDU001033433 |
| AMEX60DDU001021496 | AMEX60DDU001021496 |
| AMEX60DDU001022016 | AMEX60DDU001022016 |
| AMEX60DD022972 | LOC114789635[nr] |
| AMEX60DD053264 | PRDX3 |
| AMEX60DDU001040068 | AMEX60DDU001040068 |
| AMEX60DDU001017301 | DPX16_12726[nr] |
| AMEX60DD021515 | AMEX60DD021515 |
| AMEX60DD052617 | AMEX60DD052617 |
| AMEX60DD046397 | CPXM1 |
| AMEX60DDU001041965 | AMEX60DDU001041965 |
| AMEX60DD054960 | ORC2 |
| AMEX60DDU001031254 | AMEX60DDU001031254 |
| AMEX60DDU001029764 | AMEX60DDU001029764 |
| AMEX60DDU001019855 | E1301_TTI013099[nr] |
| AMEX60DDU001003229 | N/A |
| AMEX60DD022341 | ASNS |
| AMEX60DD018643 | CACNA1E |
| AMEX60DDU001001207 | AMEX60DDU001001207 |
| AMEX60DDU001039853 | AMEX60DDU001039853 |
| AMEX60DD007155 | ZFP91[nr] |
| AMEX60DD016230 | CLEC11A |
| AMEX60DDU001036617 | TTC21B |
| AMEX60DD006981 | LOC107123889[nr]\|PARP12[hs] |
| AMEX60DDU001040121 | AMEX60DDU001040121 |
| AMEX60DD053625 | AMEX60DD053625 |
| AMEX60DDU001014377 | AMEX60DDU001014377 |
| AMEX60DD014542 | LOC106531958[nr] |
| AMEX60DDU001020208 | AMEX60DDU001020208 |
| AMEX60DD043928 | CLTA |
| AMEX60DDU001011201 | TRANK1[nr] |
| AMEX60DDU001011097 | AMEX60DDU001011097 |
| AMEX60DDU001035869 | AMEX60DDU001035869 |
| AMEX60DD021411 | AMEX60DD021411 |
| AMEX60DD009205 | AMEX60DD009205 |
| AMEX60DDU001008433 | UY3_10192[nr] |
| AMEX60DD054037 | MSH5[nr] |
| AMEX60DD024836 | IRF2BP1 |
| AMEX60DD012693 | LOC108803023[nr]\|B3GNT9[hs] |
| AMEX60DD031742 | AMEX60DD031742 |
| AMEX60DDU001036195 | AMEX60DDU001036195 |
| AMEX60DDU001018022 | AMEX60DDU001018022 |
| AMEX60DDU001040702 | AMEX60DDU001040702 |
| AMEX60DDU001032215 | AMEX60DDU001032215 |

| | |
| --- | --- |
| AMEX60DDU001012165 | UY3_18610[nr] |
| AMEX60DD027144 | AMEX60DD027144 |
| AMEX60DD039904 | ROHU_001855[nr] |
| AMEX60DD023394 | AMEX60DD023394 |
| AMEX60DDU001007185 | LOC108799222[nr] |
| AMEX60DD003155 | AMEX60DD003155 |
| AMEX60DD019263 | RPS21 |
| AMEX60DDU001032999 | AMEX60DDU001032999 |
| AMEX60DDU001020857 | AMEX60DDU001020857 |
| AMEX60DDU001024151 | AMEX60DDU001024151 |
| AMEX60DD043826 | AMEX60DD043826 |
| AMEX60DDU001003121 | ROHU_019343[nr]\|ENV[hs] |
| AMEX60DD023000 | LOC115470863[nr]\|CES1[hs] |
| AMEX60DDU001019493 | AMEX60DDU001019493 |
| AMEX60DD015431 | DR999_PMT18437[nr] |
| AMEX60DD050874 | DPX16_9931[nr] |
| AMEX60DDU001014625 | AMEX60DDU001014625 |
| AMEX60DD036529 | CRIP3 |
| AMEX60DD041776 | LOC111188412[nr] |
| AMEX60DD047578 | SLC35A5 |
| AMEX60DDU001039573 | AMEX60DDU001039573 |
| AMEX60DD052831 | AMEX60DD052831 |
| AMEX60DDU001024498 | AMEX60DDU001024498 |
| AMEX60DD050612 | AMEX60DD050612 |
| AMEX60DDU001000606 | PARPI_0026573[nr] |
| AMEX60DDU001010431 | AMEX60DDU001010431 |
| AMEX60DD048331 | ST3GAL6 |
| AMEX60DD010540 | LOC115081443[nr]\|TMEM268[hs] |
| AMEX60DDU001010515 | LOC106702088[nr]\|ZBED9[hs] |
| AMEX60DDU001008013 | DHX36.S[nr] |
| AMEX60DDU001024056 | AMEX60DDU001024056 |
| AMEX60DD012405 | LOC114789697[nr]\|ZNF300[hs] |
| AMEX60DDU001010649 | AMEX60DDU001010649 |
| AMEX60DDU001000307 | AMEX60DDU001000307 |
| AMEX60DDU001011677 | AMEX60DDU001011677 |
| AMEX60DDU001005060 | AMEX60DDU001005060 |
| AMEX60DDU001003975 | BBIP1[nr] |
| AMEX60DD010479 | LOC111956118[nr]\|RNF5[hs] |
| AMEX60DDU001007167 | LOC102461666[nr] |
| AMEX60DD028029 | AMEX60DD028029 |
| AMEX60DD044221 | FABP2 |
| AMEX60DD014480 | H355_014607[nr]\|OAZ1[hs] |
| AMEX60DDU001018872 | AMEX60DDU001018872 |
| AMEX60DDU001018387 | AMEX60DDU001018387 |
| AMEX60DDU001038300 | AMEX60DDU001038300 |

| | |
| --- | --- |
| AMEX60DDU001007350 | AMEX60DDU001007350 |
| AMEX60DDU001039247 | AMEX60DDU001039247 |
| AMEX60DDU001026052 | LOC112842401[nr]\|ENV[hs] |
| AMEX60DD007158 | LOC115074683[nr]\|MPEG1[hs] |
| AMEX60DD020351 | PIGQ |
| AMEX60DDU001030927 | LOC102461666[nr] |
| AMEX60DD025758 | AMEX60DD025758 |
| AMEX60DDU001038339 | LOC112547415[nr] |
| AMEX60DD024401 | LOC102346949[nr]\|CDKL1[hs] |
| AMEX60DDU001014588 | AMEX60DDU001014588 |
| AMEX60DDU001037000 | LOC496091[nr]\|RTL1[hs] |
| AMEX60DDU001016570 | AMEX60DDU001016570 |
| AMEX60DDU001031944 | AMEX60DDU001031944 |
| AMEX60DDU001020082 | LOC108785838[nr] |
| AMEX60DD038145 | AMEX60DD038145 |
| AMEX60DDU001017740 | AMEX60DDU001017740 |
| AMEX60DD053544 | AMEX60DD053544 |
| AMEX60DD029926 | AMEX60DD029926 |
| AMEX60DDU001012571 | AMEX60DDU001012571 |
| AMEX60DDU001013093 | AMEX60DDU001013093 |
| AMEX60DDU001034584 | AMEX60DDU001034584 |
| AMEX60DD038499 | LOC112547415[nr] |
| AMEX60DDU001006339 | AMEX60DDU001006339 |
| AMEX60DD039880 | AMEX60DD039880 |
| AMEX60DD023959 | AMEX60DD023959 |
| AMEX60DDU001041274 | AMEX60DDU001041274 |
| AMEX60DDU001021774 | AMEX60DDU001021774 |
| AMEX60DD044441 | AMEX60DD044441 |
| AMEX60DD027993 | CD2BP2 |
| AMEX60DD004177 | RLBP1 |
| AMEX60DDU001015574 | RFNG[nr] |
| AMEX60DD030076 | LOC115079590[nr]\|LONRF1[hs] |
| AMEX60DDU001017276 | LOC102461666[nr] |
| AMEX60DDU001037049 | AMEX60DDU001037049 |
| AMEX60DD026246 | PPL |
| AMEX60DDU001011343 | XELAEV_18039149MG[nr] |
| AMEX60DD027933 | LOC113746826[nr] |
| AMEX60DD049278 | LOC115468551[nr]\|SLC46A3[hs] |
| AMEX60DD020440 | AMEX60DD020440 |
| AMEX60DDU001036751 | AMEX60DDU001036751 |
| AMEX60DD015440 | LOC115095247[nr] |
| AMEX60DDU001002705 | LOC114598017[nr]\|ACTL6A[hs] |
| AMEX60DD030814 | PRPSAP1 |
| AMEX60DD042246 | SHLD3 |
| AMEX60DDU001030370 | AMEX60DDU001030370 |

| | |
|---|---|
| AMEX60DDU001005329 | UY3_18195[nr] |
| AMEX60DD006440 | SULT4A1 |
| AMEX60DDU001006123 | AMEX60DDU001006123 |
| AMEX60DD038110 | MRPL32 |
| AMEX60DDU001011822 | AMEX60DDU001011822 |
| AMEX60DD026060 | CSPG5 |
| AMEX60DDU001001250 | AMEX60DDU001001250 |
| AMEX60DD041441 | XELAEV_18004040MG[nr] |
| AMEX60DDU001035490 | AMEX60DDU001035490 |
| AMEX60DDU001034538 | LOC106706345[nr] |
| AMEX60DDU001027087 | AMEX60DDU001027087 |
| AMEX60DD002743 | AMEX60DD002743 |
| AMEX60DD023951 | SHISA5[nr] |
| AMEX60DDU001012829 | AMEX60DDU001012829 |
| AMEX60DD014282 | YJU2 |
| AMEX60DD046268 | ZNF638 |
| AMEX60DDU001029928 | AMEX60DDU001029928 |
| AMEX60DDU001008547 | AMEX60DDU001008547 |
| AMEX60DDU001011175 | AMEX60DDU001011175 |
| AMEX60DDU001015993 | AMEX60DDU001015993 |
| AMEX60DD051161 | UBE4B[nr] |
| AMEX60DDU001038235 | LOC109070583[nr]\|HARBI1[hs] |
| AMEX60DDU001005086 | AMEX60DDU001005086 |
| AMEX60DDU001030263 | AMEX60DDU001030263 |
| AMEX60DDU001017813 | AMEX60DDU001017813 |
| AMEX60DDU001037783 | AMEX60DDU001037783 |
| AMEX60DDU001037271 | AMEX60DDU001037271 |
| AMEX60DDU001017837 | LOC115825445[nr] |
| AMEX60DD054840 | FAM222B |
| AMEX60DDU001014061 | CHCHD5 |
| AMEX60DDU001013487 | AMEX60DDU001013487 |
| AMEX60DD011446 | COQ6 |
| AMEX60DD000610 | RSRC2 |
| AMEX60DD050322 | SH3GLB2 |
| AMEX60DDU001036331 | AMEX60DDU001036331 |
| AMEX60DDU001037072 | LOC115463510[nr]\|SSR4[hs] |
| AMEX60DDU001024845 | LOC106705811[nr] |
| AMEX60DDU001015226 | AMEX60DDU001015226 |
| AMEX60DDU001014592 | AMEX60DDU001014592 |
| AMEX60DDU001018529 | LOC115468282[nr]\|TRIM39[hs] |
| AMEX60DD029207 | AMEX60DD029207 |
| AMEX60DDU001041862 | AMEX60DDU001041862 |
| AMEX60DDU001014196 | AMEX60DDU001014196 |
| AMEX60DDU001028146 | AMEX60DDU001028146 |
| AMEX60DDU001003277 | AMEX60DDU001003277 |

| | |
| --- | --- |
| AMEX60DDU001037934 | AMEX60DDU001037934 |
| AMEX60DDU001028836 | LOC115134013[nr] |
| AMEX60DDU001020846 | AMEX60DDU001020846 |
| AMEX60DDU001019832 | PARPI_0022473[nr] |
| AMEX60DDU001013556 | LOC112547415[nr] |
| AMEX60DD043477 | AMEX60DD043477 |
| AMEX60DD015663 | AMEX60DD015663 |
| AMEX60DDU001006931 | VMD2[nr] |
| AMEX60DD012595 | SPEN[nr] |
| AMEX60DDU001033678 | AMEX60DDU001033678 |
| AMEX60DD006365 | ADAMTS20 |
| AMEX60DDU001013054 | AMEX60DDU001013054 |
| AMEX60DD034333 | AMEX60DD034333 |
| AMEX60DDU001019075 | LOC106098505[nr] |
| AMEX60DD035133 | AMEX60DD035133 |
| AMEX60DDU001015784 | AMEX60DDU001015784 |
| AMEX60DDU001028853 | LOC106731654[nr] |
| AMEX60DDU001031640 | LOC108264080[nr] |
| AMEX60DDU001011968 | AMEX60DDU001011968 |
| AMEX60DD000686 | ACAD10 |
| AMEX60DDU001009159 | RASAL1[nr] |
| AMEX60DD008359 | SYCP3 |
| AMEX60DDU001018044 | LOC102361187[nr] |
| AMEX60DDU001019728 | AMEX60DDU001019728 |
| AMEX60DD008782 | FANCE[nr] |
| AMEX60DDU001039111 | AMEX60DDU001039111 |
| AMEX60DD021946 | AMEX60DD021946 |
| AMEX60DDU001006675 | TRPS1 |
| AMEX60DD053102 | ADRA2A |
| AMEX60DDU001039328 | LOC112543511[nr] |
| AMEX60DD044232 | AMEX60DD044232 |
| AMEX60DD013995 | HOMER3 |
| AMEX60DDU001040725 | AMEX60DDU001040725 |
| AMEX60DDU001014885 | AMEX60DDU001014885 |
| AMEX60DD010476 | AMEX60DD010476 |
| AMEX60DDU001008212 | AMEX60DDU001008212 |
| AMEX60DD024912 | AMEX60DD024912 |
| AMEX60DDU001017111 | AMEX60DDU001017111 |
| AMEX60DD040966 | ZNF432[nr]\|ZNF268[hs] |
| AMEX60DD008960 | SMYD3[nr] |
| AMEX60DDU001015731 | LOC115088534[nr]\|HARBI1[hs] |
| AMEX60DD016558 | AMEX60DD016558 |
| AMEX60DD047915 | AMEX60DD047915 |
| AMEX60DDU001014069 | AMEX60DDU001014069 |
| AMEX60DD023966 | OMD |

| | |
|---|---|
| AMEX60DD035936 | SRBD1 |
| AMEX60DDU001006318 | AMEX60DDU001006318 |
| AMEX60DD044442 | FKTN |
| AMEX60DDU001007819 | AMEX60DDU001007819 |
| AMEX60DD044385 | ANKRD17 |
| AMEX60DDU001030069 | AMEX60DDU001030069 |
| AMEX60DDU001020761 | AMEX60DDU001020761 |
| AMEX60DD038878 | CIDEA |
| AMEX60DDU001013023 | AMEX60DDU001013023 |
| AMEX60DDU001022581 | LOC113406115[nr]\|LOC105373926[hs] |
| AMEX60DD011307 | FBLN5[hs] |
| AMEX60DD036988 | AMEX60DD036988 |
| AMEX60DD037226 | ZBTB33 |
| AMEX60DDU001038200 | CHK1[nr] |
| AMEX60DDU001035601 | LOC106605384[nr] |
| AMEX60DD035066 | PYGB |
| AMEX60DDU001014648 | ENV[hs] |
| AMEX60DDU001023680 | AMEX60DDU001023680 |
| AMEX60DD044889 | AMEX60DD044889 |
| AMEX60DD021916 | AMEX60DD021916 |
| AMEX60DD028439 | CHD6 |
| AMEX60DD023977 | DR999_PMT12467[nr] |
| AMEX60DD020216 | LOC114789635[nr]\|ZNF850[hs] |
| AMEX60DD018338 | PTPRC |
| AMEX60DDU001017771 | N/A |
| AMEX60DDU001016443 | LOC115207110[nr] |
| AMEX60DDU001033380 | AMEX60DDU001033380 |
| AMEX60DD014544 | LOC106531958[nr] |
| AMEX60DD031872 | ICAM5 |
| AMEX60DDU001013878 | AMEX60DDU001013878 |
| AMEX60DDU001019470 | AMEX60DDU001019470 |
| AMEX60DDU001013782 | LOC112543511[nr] |
| AMEX60DDU001019168 | AMEX60DDU001019168 |
| AMEX60DDU001020141 | AMEX60DDU001020141 |
| AMEX60DDU001036487 | PARPI_0007353[nr] |
| AMEX60DD031941 | AMEX60DD031941 |
| AMEX60DD008475 | LOC115464198[nr]\|ZNF793[hs] |
| AMEX60DD023895 | AMEX60DD023895 |
| AMEX60DDU001012981 | LOC110490146[nr] |
| AMEX60DDU001024210 | LOC112547415[nr] |
| AMEX60DDU001039168 | AMEX60DDU001039168 |
| AMEX60DDU001022893 | AMEX60DDU001022893 |
| AMEX60DD000441 | DPX16_9183[nr] |
| AMEX60DDU001002483 | SNX7 |
| AMEX60DD023744 | APPL1 |

| | |
|---|---|
| AMEX60DD043868 | AB205_0030250[nr]\|HELQ[hs] |
| AMEX60DD021058 | PRAF2 |
| AMEX60DD015162 | POLR3GL |
| AMEX60DDU001025315 | AMEX60DDU001025315 |
| AMEX60DD031361 | RNF213 |
| AMEX60DD017430 | NDUFA3 |
| AMEX60DD015974 | LIN37 |
| AMEX60DDU001020542 | AMEX60DDU001020542 |
| AMEX60DDU001039429 | AMEX60DDU001039429 |
| AMEX60DDU001030427 | AMEX60DDU001030427 |
| AMEX60DD053381 | LOC103281815[nr]\|RTL1[hs] |
| AMEX60DDU001028548 | UY3_10192[nr] |
| AMEX60DD019622 | TXNDC12[hs] |
| AMEX60DD046140 | AMEX60DD046140 |
| AMEX60DDU001040893 | AMEX60DDU001040893 |
| AMEX60DD035027 | LOC114645452[nr] |
| AMEX60DDU001004974 | AMEX60DDU001004974 |
| AMEX60DD050276 | SWI5 |
| AMEX60DD012861 | AMEX60DD012861 |
| AMEX60DDU001035913 | AMEX60DDU001035913 |
| AMEX60DD049847 | PDE2A |
| AMEX60DDU001024795 | AMEX60DDU001024795 |
| AMEX60DDU001033695 | AMEX60DDU001033695 |
| AMEX60DD045978 | HGFAC |
| AMEX60DDU001028512 | AMEX60DDU001028512 |
| AMEX60DDU001032625 | AMEX60DDU001032625 |
| AMEX60DD027184 | AMEX60DD027184 |
| AMEX60DD049436 | AMEX60DD049436 |
| AMEX60DDU001006724 | AMEX60DDU001006724 |
| AMEX60DD055514 | HDAC4[nr] |
| AMEX60DDU001034638 | DPX16_9931[nr] |
| AMEX60DD053682 | AMEX60DD053682 |
| AMEX60DD037863 | AMEX60DD037863 |
| AMEX60DDU001041797 | AMEX60DDU001041797 |
| AMEX60DDU001036896 | AMEX60DDU001036896 |
| AMEX60DD011567 | SEC23A[nr] |
| AMEX60DD020528 | AMEX60DD020528 |
| AMEX60DDU001032132 | LOC108697507[nr] |
| AMEX60DDU001040824 | AMEX60DDU001040824 |
| AMEX60DDU001022603 | AMEX60DDU001022603 |
| AMEX60DDU001006222 | AMEX60DDU001006222 |
| AMEX60DDU001013009 | AMEX60DDU001013009 |
| AMEX60DDU001026479 | AMEX60DDU001026479 |
| AMEX60DDU001021887 | AMEX60DDU001021887 |
| AMEX60DDU001004655 | AMEX60DDU001004655 |

| | |
|---|---|
| AMEX60DD046870 | AMEX60DD046870 |
| AMEX60DD004314 | PTDSS2 |
| AMEX60DD053262 | AMEX60DD053262 |
| AMEX60DD025503 | AMEX60DD025503 |
| AMEX60DD000069 | AMEX60DD000069 |
| AMEX60DDU001027617 | AMEX60DDU001027617 |
| AMEX60DD054734 | LOC113657777[nr] |
| AMEX60DDU001015661 | AMEX60DDU001015661 |
| AMEX60DDU001000720 | AMEX60DDU001000720 |
| AMEX60DDU001005803 | LOC111559199[nr] |
| AMEX60DDU001041379 | OGA |
| AMEX60DDU001025692 | AMEX60DDU001025692 |
| AMEX60DDU001019971 | AMEX60DDU001019971 |
| AMEX60DDU001020882 | UY3_13470[nr] |
| AMEX60DDU001015526 | AMEX60DDU001015526 |
| AMEX60DDU001029989 | AMEX60DDU001029989 |
| AMEX60DD044164 | SNX30 |
| AMEX60DD001467 | MTERF4[nr] |
| AMEX60DDU001041322 | AMEX60DDU001041322 |
| AMEX60DD046047 | TMEM129 |
| AMEX60DD054023 | AMEX60DD054023 |
| AMEX60DD034269 | RAB32.S[nr]\|RAB32[hs] |
| AMEX60DD005132 | IFTAP |
| AMEX60DDU001001128 | LOC112547415[nr] |
| AMEX60DDU001023892 | AMEX60DDU001023892 |
| AMEX60DDU001040777 | AMEX60DDU001040777 |
| AMEX60DD035852 | CHAC2 |
| AMEX60DD032952 | AMEX60DD032952 |
| AMEX60DDU001014603 | AMEX60DDU001014603 |
| AMEX60DDU001040642 | AMEX60DDU001040642 |
| AMEX60DDU001038531 | SLCO5A1[hs] |
| AMEX60DD005857 | AMEX60DD005857 |
| AMEX60DD005915 | AMEX60DD005915 |
| AMEX60DDU001038443 | AMEX60DDU001038443 |
| AMEX60DD031667 | WIZ |
| AMEX60DDU001003249 | AMEX60DDU001003249 |
| AMEX60DD030252 | LOC107650998[nr]\|PCDHGA5[hs] |
| AMEX60DD024942 | ATG2A |
| AMEX60DDU001017790 | AMEX60DDU001017790 |
| AMEX60DD024330 | LOC115480150[nr]\|MED29[hs] |
| AMEX60DDU001010543 | AMEX60DDU001010543 |
| AMEX60DD012374 | LOC115094268[nr]\|ZNF419[hs] |
| AMEX60DD012072 | SYNJ1.L[nr]\|LOC340211[hs] |
| AMEX60DDU001039273 | AMEX60DDU001039273 |
| AMEX60DDU001016742 | AMEX60DDU001016742 |

| | |
|---|---|
| AMEX60DDU001023777 | HNRNPA1[nr] |
| AMEX60DDU001006622 | AMEX60DDU001006622 |
| AMEX60DDU001023590 | ROHU_019343[nr]\|ENV[hs] |
| AMEX60DDU001009241 | PARPI_0017348[nr] |
| AMEX60DDU001030389 | AMEX60DDU001030389 |
| AMEX60DDU001028174 | AMEX60DDU001028174 |
| AMEX60DDU001017767 | AMEX60DDU001017767 |
| AMEX60DDU001024284 | AMEX60DDU001024284 |
| AMEX60DD008810 | TBC1D22B |
| AMEX60DD019114 | SLC25A24[nr] |
| AMEX60DD000901 | HSCB |
| AMEX60DD028646 | AMEX60DD028646 |
| AMEX60DDU001001186 | AMEX60DDU001001186 |
| AMEX60DD037823 | AMEX60DD037823 |
| AMEX60DD025910 | AMEX60DD025910 |
| AMEX60DDU001003481 | AMEX60DDU001003481 |
| AMEX60DDU001039181 | AMEX60DDU001039181 |
| AMEX60DDU001039002 | AMEX60DDU001039002 |
| AMEX60DD029256 | CBX7[nr] |
| AMEX60DD037368 | AMEX60DD037368 |
| AMEX60DDU001041535 | LOC114670528[nr]\|PRPF6[hs] |
| AMEX60DDU001036573 | AMEX60DDU001036573 |
| AMEX60DDU001003848 | AMEX60DDU001003848 |
| AMEX60DD054758 | LOC115096548[nr]\|TRPV1[hs] |
| AMEX60DDU001041236 | LOC114595149[nr] |
| AMEX60DDU001013311 | AMEX60DDU001013311 |
| AMEX60DDU001037598 | AMEX60DDU001037598 |
| AMEX60DDU001020462 | OGDH[hs] |
| AMEX60DDU001020176 | AMEX60DDU001020176 |
| AMEX60DDU001020471 | AMEX60DDU001020471 |
| AMEX60DD055512 | TWIST2 |
| AMEX60DDU001009997 | AMEX60DDU001009997 |
| AMEX60DD006268 | HDAC10[nr] |
| AMEX60DDU001000257 | AMEX60DDU001000257 |
| AMEX60DD031203 | AMEX60DD031203 |
| AMEX60DDU001008705 | NAP1L1.S[nr] |
| AMEX60DD008970 | AMEX60DD008970 |
| AMEX60DDU001029312 | AMEX60DDU001029312 |
| AMEX60DDU001002848 | AMEX60DDU001002848 |
| AMEX60DD054668 | GDPD1 |
| AMEX60DD009200 | SYPL2 |
| AMEX60DD020724 | PARPI_0027357[nr] |
| AMEX60DD051336 | AMEX60DD051336 |
| AMEX60DDU001042276 | AMEX60DDU001042276 |
| AMEX60DDU001013457 | AMEX60DDU001013457 |

| | |
| --- | --- |
| AMEX60DDU001034268 | LOC115388170[nr] |
| AMEX60DDU001039621 | AMEX60DDU001039621 |
| AMEX60DDU001036249 | AMEX60DDU001036249 |
| AMEX60DD032411 | AMEX60DD032411 |
| AMEX60DDU001000023 | AMEX60DDU001000023 |
| AMEX60DD009070 | LOC110071128[nr] |
| AMEX60DD023603 | AMEX60DD023603 |
| AMEX60DDU001021217 | D9C73_028124[nr] |
| AMEX60DD001298 | AMEX60DD001298 |
| AMEX60DDU001018812 | LOC115088521[nr] |
| AMEX60DD049826 | LOC115468348[nr]\|LIPT2[hs] |
| AMEX60DD027140 | ANGPT4[nr]\|ANGPT1[hs] |
| AMEX60DDU001039665 | LOC111190061[nr] |
| AMEX60DDU001011825 | AMEX60DDU001011825 |
| AMEX60DD036582 | L345_15541[nr] |
| AMEX60DDU001012610 | AMEX60DDU001012610 |
| AMEX60DDU001033658 | COLGALT1_2[nr] |
| AMEX60DDU001041413 | AMEX60DDU001041413 |
| AMEX60DD050069 | TIMM10B |
| AMEX60DDU001028648 | AMEX60DDU001028648 |
| AMEX60DD019326 | LOC105357518[nr] |
| AMEX60DD018935 | ADGRL4 |
| AMEX60DDU001007225 | LOC112545658[nr] |
| AMEX60DDU001035645 | LOC104396253[nr] |
| AMEX60DD040918 | AMEX60DD040918 |
| AMEX60DD016167 | NDUFA4 |
| AMEX60DDU001008639 | LOC114427641[nr] |
| AMEX60DDU001000141 | AMEX60DDU001000141 |
| AMEX60DDU001005973 | AMEX60DDU001005973 |
| AMEX60DDU001041479 | LOC107554740[nr]\|HARBI1[hs] |
| AMEX60DDU001017935 | D4764_20G0008310[nr] |
| AMEX60DDU001023731 | LOC114430585[nr] |
| AMEX60DD051748 | TM9SF3 |
| AMEX60DD035017 | GSONMT00059513001[nr] |
| AMEX60DDU001005741 | AMEX60DDU001005741 |
| AMEX60DD001361 | POLD2 |
| AMEX60DD026774 | C1R[nr] |
| AMEX60DDU001000560 | LOC102361187[nr] |
| AMEX60DDU001005355 | AMEX60DDU001005355 |
| AMEX60DDU001022937 | AMEX60DDU001022937 |
| AMEX60DD023573 | D5F01_LYC25363[nr] |
| AMEX60DD032088 | AMEX60DD032088 |
| AMEX60DDU001018945 | AMEX60DDU001018945 |
| AMEX60DDU001035353 | AMEX60DDU001035353 |
| AMEX60DDU001002521 | AMEX60DDU001002521 |

| | |
|---|---|
| AMEX60DDU001001867 | AMEX60DDU001001867 |
| AMEX60DDU001002617 | AMEX60DDU001002617 |
| AMEX60DD010522 | LOC115466211[nr]\|NELFE[hs] |
| AMEX60DD044339 | LOC104257006[nr]\|FOCAD[hs] |
| AMEX60DD022640 | GGCT |
| AMEX60DD006598 | ARMT1 |
| AMEX60DDU001017684 | AMEX60DDU001017684 |
| AMEX60DD030644 | PMP22 |
| AMEX60DDU001008972 | AMEX60DDU001008972 |
| AMEX60DDU001016914 | AMEX60DDU001016914 |
| AMEX60DD046802 | NDUFV3 |
| AMEX60DD000678 | CUX2 |
| AMEX60DDU001017552 | AMEX60DDU001017552 |
| AMEX60DD005718 | AMEX60DD005718 |
| AMEX60DDU001028992 | TERF2IP |
| AMEX60DDU001029825 | AMEX60DDU001029825 |
| AMEX60DDU001008261 | AMEX60DDU001008261 |
| AMEX60DD013537 | ROHU_037325[nr]\|NYNRIN[hs] |
| AMEX60DD046552 | AMEX60DD046552 |
| AMEX60DDU001041197 | AMEX60DDU001041197 |
| AMEX60DD019903 | AMEX60DD019903 |
| AMEX60DDU001016618 | AMEX60DDU001016618 |
| AMEX60DDU001012897 | AMEX60DDU001012897 |
| AMEX60DD015638 | LOC108800614[nr]\|HSD17B2[hs] |
| AMEX60DDU001033082 | UY3_10192[nr] |
| AMEX60DDU001019366 | HNRNPA1[nr] |
| AMEX60DD032061 | AMEX60DD032061 |
| AMEX60DD021095 | LOC115096381[nr] |
| AMEX60DDU001006668 | AMEX60DDU001006668 |
| AMEX60DD030894 | CASKIN2[nr] |
| AMEX60DD023202 | LOC115091155[nr]\|MAPK12[hs] |
| AMEX60DD055716 | B3GALT1 |
| AMEX60DD013625 | AMEX60DD013625 |
| AMEX60DD039913 | LOC115088534[nr]\|HARBI1[hs] |
| AMEX60DDU001012962 | AMEX60DDU001012962 |
| AMEX60DDU001001379 | E1301_TTI003913[nr]\|LOC340211[hs] |
| AMEX60DD029397 | LOC115094715[nr]\|ZNF684[hs] |
| AMEX60DDU001021473 | LOC102461666[nr] |
| AMEX60DDU001007589 | LOC111188456[nr] |
| AMEX60DDU001027512 | AMEX60DDU001027512 |
| AMEX60DD018780 | AMEX60DD018780 |
| AMEX60DD004505 | DUSP8 |
| AMEX60DDU001006044 | AMEX60DDU001006044 |
| AMEX60DD047363 | AMEX60DD047363 |
| AMEX60DD013925 | TSSK6 |

| | |
| --- | --- |
| AMEX60DDU001028596 | PARPI_0006348[nr] |
| AMEX60DD054025 | FEZ1 |
| AMEX60DD036337 | AMEX60DD036337 |
| AMEX60DDU001005829 | AMEX60DDU001005829 |
| AMEX60DDU001023369 | AMEX60DDU001023369 |
| AMEX60DDU001032364 | LOC112545658[nr] |
| AMEX60DDU001024947 | LOC110946875[nr]\|TMEM161B[hs] |
| AMEX60DD047389 | AMEX60DD047389 |
| AMEX60DDU001032234 | AMEX60DDU001032234 |
| AMEX60DDU001012221 | AMEX60DDU001012221 |
| AMEX60DDU001004624 | AMEX60DDU001004624 |
| AMEX60DDU001032501 | AMEX60DDU001032501 |
| AMEX60DD053415 | LOC115094265[nr]\|ZNF467[hs] |
| AMEX60DDU001016628 | AMEX60DDU001016628 |
| AMEX60DDU001030214 | WDR3[nr] |
| AMEX60DD015705 | DAPK2[hs] |
| AMEX60DDU001009068 | AMEX60DDU001009068 |
| AMEX60DDU001002554 | AMEX60DDU001002554 |
| AMEX60DD044660 | TET2 |
| AMEX60DD041181 | CCNB1[hs] |
| AMEX60DDU001022449 | ROHU_026156[nr] |
| AMEX60DDU001017803 | ELMOD1 |
| AMEX60DDU001030234 | AMEX60DDU001030234 |
| AMEX60DD043393 | AMEX60DD043393 |
| AMEX60DDU001006088 | VMD2[nr] |
| AMEX60DDU001029373 | AMEX60DDU001029373 |
| AMEX60DD024017 | AMEX60DD024017 |
| AMEX60DD014306 | PIAS4 |
| AMEX60DDU001002319 | AMEX60DDU001002319 |
| AMEX60DDU001023685 | DHX36.S[nr] |
| AMEX60DD014512 | AMEX60DD014512 |
| AMEX60DDU001006632 | ROHU_016906[nr] |
| AMEX60DD031839 | COL5A3[nr]\|COL5A1[hs] |
| AMEX60DD037201 | AMEX60DD037201 |
| AMEX60DDU001022293 | AMEX60DDU001022293 |
| AMEX60DDU001041691 | AMEX60DDU001041691 |
| AMEX60DD017097 | LOC104530325[nr]\|ACSF3[hs] |
| AMEX60DD039459 | TYMS[nr] |
| AMEX60DD024253 | GMPPB |
| AMEX60DDU001041780 | AMEX60DDU001041780 |
| AMEX60DD050284 | PTGES2[nr] |
| AMEX60DD003683 | AMEX60DD003683 |
| AMEX60DD049895 | LOC115091774[nr]\|TAF10[hs] |
| AMEX60DDU001004827 | AMEX60DDU001004827 |
| AMEX60DDU001023927 | AMEX60DDU001023927 |

| | |
|---|---|
| AMEX60DDU001037754 | AMEX60DDU001037754 |
| AMEX60DD010847 | AMEX60DD010847 |
| AMEX60DDU001001552 | AMEX60DDU001001552 |
| AMEX60DDU001029194 | AMEX60DDU001029194 |
| AMEX60DDU001032923 | AMEX60DDU001032923 |
| AMEX60DD008607 | LOC115074012[nr] |
| AMEX60DDU001007360 | AMEX60DDU001007360 |
| AMEX60DDU001017563 | AMEX60DDU001017563 |
| AMEX60DD052233 | ZCCHC24 |
| AMEX60DDU001017713 | LOC115388170[nr] |
| AMEX60DDU001006636 | AMEX60DDU001006636 |
| AMEX60DD001419 | TMEM230 |
| AMEX60DDU001026956 | AMEX60DDU001026956 |
| AMEX60DDU001016944 | AMEX60DDU001016944 |
| AMEX60DD038895 | AMEX60DD038895 |
| AMEX60DDU001022369 | AMEX60DDU001022369 |
| AMEX60DDU001022574 | AMEX60DDU001022574 |
| AMEX60DD004473 | BRSK2 |
| AMEX60DD009542 | TM9SF1[nr] |
| AMEX60DD056033 | LOC115093501[nr]\|C2ORF76[hs] |
| AMEX60DDU001035522 | LOC115567755[nr] |
| AMEX60DDU001029037 | AMEX60DDU001029037 |
| AMEX60DD053600 | FLI1 |
| AMEX60DD002030 | AMEX60DD002030 |
| AMEX60DD037834 | NORA[nr]\|PHAX[hs] |
| AMEX60DD037503 | AMEX60DD037503 |
| AMEX60DD046731 | NPM1[nr] |
| AMEX60DDU001038886 | LOC103060764[nr]\|ZNF268[hs] |
| AMEX60DD044959 | USP38 |
| AMEX60DDU001023379 | AMEX60DDU001023379 |
| AMEX60DDU001027499 | AMEX60DDU001027499 |
| AMEX60DDU001042067 | LOC102461666[nr] |
| AMEX60DDU001013830 | AMEX60DDU001013830 |
| AMEX60DD009849 | AMEX60DD009849 |
| AMEX60DDU001021756 | AMEX60DDU001021756 |
| AMEX60DD055676 | PDK1 |
| AMEX60DD040315 | AMEX60DD040315 |
| AMEX60DDU001009734 | AMEX60DDU001009734 |
| AMEX60DDU001001165 | LOC115467692[nr] |
| AMEX60DDU001021696 | AMEX60DDU001021696 |
| AMEX60DDU001039741 | AMEX60DDU001039741 |
| AMEX60DD021574 | ACTR3B |
| AMEX60DDU001003364 | AMEX60DDU001003364 |
| AMEX60DDU001000616 | D9C73_028345[nr] |
| AMEX60DDU001009970 | AMEX60DDU001009970 |

| | |
| --- | --- |
| AMEX60DDU001028363 | AMEX60DDU001028363 |
| AMEX60DD056446 | ZNF182[nr]\|ZNF300[hs] |
| AMEX60DDU001038122 | VWA8[nr] |
| AMEX60DDU001010428 | AMEX60DDU001010428 |
| AMEX60DD017026 | AMEX60DD017026 |
| AMEX60DDU001025225 | AMEX60DDU001025225 |
| AMEX60DDU001020551 | AMEX60DDU001020551 |
| AMEX60DD009334 | LRP10 |
| AMEX60DDU001009779 | LOC277923[nr]\|UNKNOWN[hs] |
| AMEX60DDU001014953 | AMEX60DDU001014953 |
| AMEX60DDU001015938 | EPG5 |
| AMEX60DD023308 | LOC109107496[nr]\|ATP8B2[hs] |
| AMEX60DD018941 | LOC115081673[nr]\|IFI44[hs] |
| AMEX60DD012721 | AMEX60DD012721 |
| AMEX60DD023768 | LOC106890681[nr]\|MAGI1[hs] |
| AMEX60DD043577 | RPL32 |
| AMEX60DDU001028088 | AMEX60DDU001028088 |
| AMEX60DDU001030227 | AMEX60DDU001030227 |
| AMEX60DDU001004789 | AMEX60DDU001004789 |
| AMEX60DDU001018128 | AMEX60DDU001018128 |
| AMEX60DD011478 | AMEX60DD011478 |
| AMEX60DD020570 | LOC102946426[nr] |
| AMEX60DD039148 | TIMM21.L[nr]\|TIMM21[hs] |
| AMEX60DDU001017590 | AMEX60DDU001017590 |
| AMEX60DD020550 | AMEX60DD020550 |
| AMEX60DD025287 | MACROD1 |
| AMEX60DD010995 | LOC115094349[nr]\|ZNF543[hs] |
| AMEX60DD000569 | GTF2H3 |
| AMEX60DDU001029349 | AMEX60DDU001029349 |
| AMEX60DDU001032470 | AMEX60DDU001032470 |
| AMEX60DD032028 | DR999_PMT19754[nr]\|KCNT1[hs] |
| AMEX60DDU001012035 | AMEX60DDU001012035 |
| AMEX60DDU001009579 | AMEX60DDU001009579 |
| AMEX60DDU001041842 | AMEX60DDU001041842 |
| AMEX60DDU001000309 | AMEX60DDU001000309 |
| AMEX60DDU001030071 | VMD2[nr] |
| AMEX60DD035915 | TTC7A |
| AMEX60DD015459 | CIAPIN1 |
| AMEX60DD026569 | LOC113408079[nr] |
| AMEX60DDU001022058 | AMEX60DDU001022058 |
| AMEX60DDU001037827 | AMEX60DDU001037827 |
| AMEX60DDU001001131 | LOC112545658[nr] |
| AMEX60DD006855 | AMEX60DD006855 |
| AMEX60DDU001006475 | SMYD3 |
| AMEX60DD052929 | AMEX60DD052929 |

| | |
|---|---|
| AMEX60DD025925 | PRPSAP2 |
| AMEX60DDU001041138 | AMEX60DDU001041138 |
| AMEX60DD014816 | AMEX60DD014816 |
| AMEX60DD029088 | UBN2 |
| AMEX60DD042809 | COMMD10.L[nr]\|COMMD10[hs] |
| AMEX60DDU001027508 | AMEX60DDU001027508 |
| AMEX60DDU001037904 | LOC115355586[nr] |
| AMEX60DDU001015410 | AMEX60DDU001015410 |
| AMEX60DDU001006487 | LOC114772546[nr] |
| AMEX60DD022847 | VAMP7 |
| AMEX60DD047267 | AMEX60DD047267 |
| AMEX60DDU001024762 | LOC115075634[nr] |
| AMEX60DD009850 | LOC115073897[nr]\|NMT1[hs] |
| AMEX60DDU001024205 | LOC115088534[nr]\|HARBI1[hs] |
| AMEX60DDU001020146 | ROHU_022208[nr] |
| AMEX60DD029234 | MGAT3 |
| AMEX60DD030840 | ACOX1 |
| AMEX60DDU001041593 | AMEX60DDU001041593 |
| AMEX60DD034354 | AMEX60DD034354 |
| AMEX60DDU001014029 | LOC112547415[nr] |
| AMEX60DD022230 | DR999_PMT09515[nr]\|ACCS[hs] |
| AMEX60DD031572 | SEC61G |
| AMEX60DD038506 | KIF13A |
| AMEX60DDU001011528 | AMEX60DDU001011528 |
| AMEX60DD025411 | LOC112109658[nr]\|DACT2[hs] |
| AMEX60DD046442 | AMEX60DD046442 |
| AMEX60DDU001019235 | AMEX60DDU001019235 |
| AMEX60DDU001039513 | AMEX60DDU001039513 |
| AMEX60DD013893 | UY3_18758[nr]\|NR2F6[hs] |
| AMEX60DD027650 | AMEX60DD027650 |
| AMEX60DD047212 | AMEX60DD047212 |
| AMEX60DDU001005564 | D9C73_028124[nr] |
| AMEX60DD025666 | CCDC120 |
| AMEX60DDU001034823 | AMEX60DDU001034823 |
| AMEX60DDU001032262 | AMEX60DDU001032262 |
| AMEX60DDU001024376 | LOC112842973[nr] |
| AMEX60DD005648 | AMEX60DD005648 |
| AMEX60DDU001026794 | LOC107289552[nr] |
| AMEX60DDU001028619 | AMEX60DDU001028619 |
| AMEX60DD011140 | RPS6KL1 |
| AMEX60DDU001004233 | PARPI_0013120[nr] |
| AMEX60DDU001020942 | AMEX60DDU001020942 |
| AMEX60DDU001030302 | XELAEV_18022061MG[nr] |
| AMEX60DDU001004002 | LOC114150198[nr]\|ENV[hs] |
| AMEX60DDU001006918 | AMEX60DDU001006918 |

| | |
|---|---|
| AMEX60DDU001004872 | PNISR |
| AMEX60DD047369 | RWDD2B |
| AMEX60DD029405 | AMEX60DD029405 |
| AMEX60DD041559 | AMEX60DD041559 |
| AMEX60DDU001019071 | FQN60_016711[nr]|LOC340211[hs] |
| AMEX60DD039883 | PRC1.2.S[nr]|PRC1[hs] |
| AMEX60DDU001029805 | AMEX60DDU001029805 |
| AMEX60DDU001020089 | LOC112545658[nr] |
| AMEX60DD015802 | AMEX60DD015802 |
| AMEX60DD040915 | AMEX60DD040915 |
| AMEX60DD042933 | WNT8[nr]|WNT8B[hs] |
| AMEX60DD013473 | EEF1A1[hs] |
| AMEX60DDU001002645 | AMEX60DDU001002645 |
| AMEX60DDU001026022 | AMEX60DDU001026022 |
| AMEX60DDU001020996 | ORF2P[nr] |
| AMEX60DD030371 | DOCK2 |
| AMEX60DDU001029052 | AMEX60DDU001029052 |
| AMEX60DD048206 | AMEX60DD048206 |
| AMEX60DDU001015911 | AMEX60DDU001015911 |
| AMEX60DDU001010266 | AMEX60DDU001010266 |
| AMEX60DD027630 | SERINC3 |
| AMEX60DD041579 | LLAP_9651[nr]|DCTN3[hs] |
| AMEX60DDU001031669 | AMEX60DDU001031669 |
| AMEX60DD029682 | SENP1 |
| AMEX60DD020105 | AMEX60DD020105 |
| AMEX60DD035697 | AMEX60DD035697 |
| AMEX60DD005516 | CIB84_010776[nr]|TAF12[hs] |
| AMEX60DDU001018440 | LOC108698892[nr] |
| AMEX60DDU001004667 | AMEX60DDU001004667 |
| AMEX60DDU001006713 | AMEX60DDU001006713 |
| AMEX60DDU001013886 | AMEX60DDU001013886 |
| AMEX60DDU001039375 | AMEX60DDU001039375 |
| AMEX60DDU001016870 | AMEX60DDU001016870 |
| AMEX60DDU001007908 | AMEX60DDU001007908 |
| AMEX60DD044331 | LOC112543511[nr] |
| AMEX60DDU001003148 | AMEX60DDU001003148 |
| AMEX60DD017271 | MBOAT7[hs] |
| AMEX60DD025493 | AMEX60DD025493 |
| AMEX60DDU001030832 | LOC113635453[nr] |
| AMEX60DDU001000409 | AMEX60DDU001000409 |
| AMEX60DDU001028800 | AMEX60DDU001028800 |
| AMEX60DD054768 | NCOR1 |
| AMEX60DD022670 | AMEX60DD022670 |
| AMEX60DD040382 | AMEX60DD040382 |
| AMEX60DDU001001442 | AMEX60DDU001001442 |

| | |
|---|---|
| AMEX60DDU001035450 | AMEX60DDU001035450 |
| AMEX60DDU001031767 | DPX16_22564[nr] |
| AMEX60DD015020 | AMEX60DD015020 |
| AMEX60DDU001000827 | AMEX60DDU001000827 |
| AMEX60DD021190 | AMEX60DD021190 |
| AMEX60DD001059 | AMEX60DD001059 |
| AMEX60DD054344 | AB205_0089240[nr]\|DAZAP2[hs] |
| AMEX60DD037493 | AMEX60DD037493 |
| AMEX60DDU001028168 | AMEX60DDU001028168 |
| AMEX60DDU001017886 | AMEX60DDU001017886 |
| AMEX60DDU001025967 | AMEX60DDU001025967 |
| AMEX60DD054199 | AMEX60DD054199 |
| AMEX60DDU001025052 | LOC107575093[nr] |
| AMEX60DD048050 | AMEX60DD048050 |
| AMEX60DD039833 | E1301_TTI013099[nr] |
| AMEX60DDU001014943 | AMEX60DDU001014943 |
| AMEX60DD003653 | ZNF280D |
| AMEX60DD031974 | HNRNPA1[nr] |
| AMEX60DD025916 | RPL15 |
| AMEX60DDU001009343 | LOC106703991[nr] |
| AMEX60DD032103 | M91_07242[nr] |
| AMEX60DDU001015360 | KIAA0895 |
| AMEX60DD048844 | AMEX60DD048844 |
| AMEX60DDU001015097 | AMEX60DDU001015097 |
| AMEX60DDU001037326 | AMEX60DDU001037326 |
| AMEX60DDU001031967 | AMEX60DDU001031967 |
| AMEX60DD012432 | LOC114803231[nr]\|ZNF583[hs] |
| AMEX60DDU001005282 | AMEX60DDU001005282 |
| AMEX60DD056207 | AMEX60DD056207 |
| AMEX60DDU001003697 | AMEX60DDU001003697 |
| AMEX60DDU001025671 | AMEX60DDU001025671 |
| AMEX60DDU001038657 | AMEX60DDU001038657 |
| AMEX60DDU001019943 | AMEX60DDU001019943 |
| AMEX60DDU001025487 | AMEX60DDU001025487 |
| AMEX60DDU001017059 | AMEX60DDU001017059 |
| AMEX60DDU001021092 | LOC102461666[nr] |
| AMEX60DD016256 | IRF3 |
| AMEX60DD027090 | GMEB2 |
| AMEX60DD007818 | AMEX60DD007818 |
| AMEX60DD017643 | PEPD |
| AMEX60DDU001042149 | AMEX60DDU001042149 |
| AMEX60DDU001034689 | AMEX60DDU001034689 |
| AMEX60DDU001029785 | LOC112844208[nr] |
| AMEX60DDU001011037 | D9C73_028124[nr] |
| AMEX60DD056650 | LOC114789697[nr]\|ZNF551[hs] |

| | |
|---|---|
| AMEX60DDU001023652 | AMEX60DDU001023652 |
| AMEX60DDU001029885 | AMEX60DDU001029885 |
| AMEX60DD044638 | AMEX60DD044638 |
| AMEX60DDU001013590 | XELAEV_18030946MG[nr] |
| AMEX60DDU001027168 | AMEX60DDU001027168 |
| AMEX60DD003730 | DMXL2 |
| AMEX60DD002773 | POLR3D |
| AMEX60DD056061 | LOC102573702[nr]\|TGFBR2[hs] |
| AMEX60DD047146 | AMEX60DD047146 |
| AMEX60DD000704 | HECTD4[nr]\|KIAA0614[hs] |
| AMEX60DDU001033225 | LOC112545658[nr] |
| AMEX60DDU001011633 | AMEX60DDU001011633 |
| AMEX60DD037258 | LOC102350019[nr] |
| AMEX60DD042872 | CEP120 |
| AMEX60DD024019 | MKRN2 |
| AMEX60DDU001040717 | E1301_TTI013651[nr] |
| AMEX60DDU001012227 | LOC112117576[nr] |
| AMEX60DD012788 | AMEX60DD012788 |
| AMEX60DD012790 | AMEX60DD012790 |
| AMEX60DD014725 | AMEX60DD014725 |
| AMEX60DD016220 | AMEX60DD016220 |
| AMEX60DD016654 | AMEX60DD016654 |
| AMEX60DDU001021548 | AMEX60DDU001021548 |
| AMEX60DD014322 | ATCAY |
| AMEX60DDU001001491 | LOC112843718[nr] |
| AMEX60DD026957 | GID8 |
| AMEX60DD034628 | GPR137B |
| AMEX60DDU001021975 | AMEX60DDU001021975 |
| AMEX60DD040674 | RHPN1 |
| AMEX60DDU001004483 | LOC111946802[nr] |
| AMEX60DD034213 | EIF2AK2[nr] |
| AMEX60DDU001001327 | LOC115088534[nr] |
| AMEX60DD037702 | DIAPH2 |
| AMEX60DD040804 | LOC115460442[nr]\|ZNFX1[hs] |
| AMEX60DD021745 | CCNY |
| AMEX60DDU001001732 | AMEX60DDU001001732 |
| AMEX60DDU001030465 | AMEX60DDU001030465 |
| AMEX60DDU001020957 | AMEX60DDU001020957 |
| AMEX60DD012108 | DUI87_23084[nr]\|SLC39A9[hs] |
| AMEX60DD029761 | AMEX60DD029761 |
| AMEX60DD050037 | LOC109071544[nr]\|TRPM2[hs] |
| AMEX60DD051035 | AMEX60DD051035 |
| AMEX60DD023487 | RBSN |
| AMEX60DDU001021295 | AMEX60DDU001021295 |
| AMEX60DDU001003393 | LOC112842973[nr] |

| | |
| --- | --- |
| AMEX60DDU001038526 | AMEX60DDU001038526 |
| AMEX60DD047953 | SYAP1 |
| AMEX60DDU001011835 | AMEX60DDU001011835 |
| AMEX60DD007212 | AMEX60DD007212 |
| AMEX60DDU001015355 | AMEX60DDU001015355 |
| AMEX60DD049604 | AMEX60DD049604 |
| AMEX60DDU001009243 | LOC102461666[nr] |
| AMEX60DD004637 | AMEX60DD004637 |
| AMEX60DD044394 | PLPPR1 |
| AMEX60DD028885 | LOC106862514[nr]\|SLC22A5[hs] |
| AMEX60DDU001003781 | AMEX60DDU001003781 |
| AMEX60DDU001003981 | AMEX60DDU001003981 |
| AMEX60DDU001017505 | AMEX60DDU001017505 |
| AMEX60DD001766 | SERPINI1 |
| AMEX60DDU001011951 | AMEX60DDU001011951 |
| AMEX60DDU001032714 | LOC114156188[nr] |
| AMEX60DDU001037026 | AMEX60DDU001037026 |
| AMEX60DD056060 | OSBPL11 |
| AMEX60DDU001026016 | AMEX60DDU001026016 |
| AMEX60DD040566 | AMEX60DD040566 |
| AMEX60DDU001026669 | AMEX60DDU001026669 |
| AMEX60DDU001000656 | LOC115088668[nr] |
| AMEX60DDU001001073 | GSONMT00006483001[nr]\|LOC100130764[hs] |
| AMEX60DDU001036672 | AMEX60DDU001036672 |
| AMEX60DD013688 | LOC115638505[nr]\|ZNF551[hs] |
| AMEX60DD027854 | ZNF346 |
| AMEX60DDU001026110 | AMEX60DDU001026110 |
| AMEX60DDU001041802 | AMEX60DDU001041802 |
| AMEX60DDU001016633 | D9C73_028124[nr] |
| AMEX60DD056811 | LOC107571010[nr]\|ZNF613[hs] |
| AMEX60DDU001013224 | AMEX60DDU001013224 |
| AMEX60DDU001035300 | AMEX60DDU001035300 |
| AMEX60DD024781 | AMEX60DD024781 |
| AMEX60DD035230 | AMEX60DD035230 |
| AMEX60DD036116 | AMEX60DD036116 |
| AMEX60DD042775 | AMEX60DD042775 |
| AMEX60DD037222 | LAMP2 |
| AMEX60DD046497 | LOC115461225[nr]\|DBN1[hs] |
| AMEX60DDU001001651 | LOC108803349[nr] |
| AMEX60DD012908 | LOC113746826[nr] |
| AMEX60DDU001023535 | AMEX60DDU001023535 |
| AMEX60DD034593 | AMEX60DD034593 |
| AMEX60DDU001027699 | AMEX60DDU001027699 |
| AMEX60DD020484 | LOC102939338[nr] |
| AMEX60DDU001010825 | AMEX60DDU001010825 |

| | |
|---|---|
| AMEX60DDU001034197 | AMEX60DDU001034197 |
| AMEX60DD051716 | LOC110149520[nr]\|P4HA1[hs] |
| AMEX60DDU001009272 | AMEX60DDU001009272 |
| AMEX60DD028461 | LOC115475680[nr]\|CHMP4B[hs] |
| AMEX60DDU001027312 | AMEX60DDU001027312 |
| AMEX60DDU001014980 | LOC112543511[nr] |
| AMEX60DD017917 | AMEX60DD017917 |
| AMEX60DD023850 | AMEX60DD023850 |
| AMEX60DD006068 | TMEM234 |
| AMEX60DD003546 | LOC102345372[nr] |
| AMEX60DDU001036657 | AMEX60DDU001036657 |
| AMEX60DD007987 | LRRC4 |
| AMEX60DD015405 | ARL2BP |
| AMEX60DD008228 | IRAK3[nr] |
| AMEX60DD006560 | LOC102461666[nr] |
| AMEX60DDU001039599 | NAG13[hs] |
| AMEX60DD050194 | LOC103306706[nr]\|ZNF180[hs] |
| AMEX60DDU001010661 | AMEX60DDU001010661 |
| AMEX60DDU001015852 | AMEX60DDU001015852 |
| AMEX60DDU001036881 | AMEX60DDU001036881 |
| AMEX60DD000074 | STX2 |
| AMEX60DDU001011896 | AMEX60DDU001011896 |
| AMEX60DD033688 | LOC102445988[nr] |
| AMEX60DDU001032707 | AMEX60DDU001032707 |
| AMEX60DD056472 | LOC114595130[nr]\|ZNF721[hs] |
| AMEX60DD048234 | AMEX60DD048234 |
| AMEX60DDU001013353 | IP6K3[nr] |
| AMEX60DDU001003670 | AMEX60DDU001003670 |
| AMEX60DDU001039017 | AMEX60DDU001039017 |
| AMEX60DDU001029626 | XELAEV_18028061MG[nr] |
| AMEX60DD006195 | LOC108415789[nr]\|ZNF268[hs] |
| AMEX60DDU001002222 | LOC111609560[nr] |
| AMEX60DDU001033785 | AMEX60DDU001033785 |
| AMEX60DD026573 | AMEX60DD026573 |
| AMEX60DDU001008649 | AMEX60DDU001008649 |
| AMEX60DD041826 | ZNF532 |
| AMEX60DD022884 | FAAH2 |
| AMEX60DD054842 | AMEX60DD054842 |
| AMEX60DD051093 | MFN2 |
| AMEX60DDU001022424 | AMEX60DDU001022424 |
| AMEX60DD047422 | AMEX60DD047422 |
| AMEX60DDU001017169 | AMEX60DDU001017169 |
| AMEX60DD050810 | TRIM32 |
| AMEX60DDU001004638 | AMEX60DDU001004638 |
| AMEX60DDU001002950 | AMEX60DDU001002950 |

| | |
|---|---|
| AMEX60DD051445 | RPL22[nr] |
| AMEX60DDU001006543 | AMEX60DDU001006543 |
| AMEX60DD025662 | AMEX60DD025662 |
| AMEX60DDU001025006 | AMEX60DDU001025006 |
| AMEX60DDU001008715 | AMEX60DDU001008715 |
| AMEX60DDU001019613 | AMEX60DDU001019613 |
| AMEX60DDU001014668 | AMEX60DDU001014668 |
| AMEX60DD036196 | CNIH4 |
| AMEX60DDU001038649 | AMEX60DDU001038649 |
| AMEX60DDU001037022 | AMEX60DDU001037022 |
| AMEX60DDU001005193 | AMEX60DDU001005193 |
| AMEX60DDU001018000 | LOC112432775[nr] |
| AMEX60DD009725 | KCNH6[nr]\|KCNH2[hs] |
| AMEX60DD026952 | AMEX60DD026952 |
| AMEX60DDU001004768 | AMEX60DDU001004768 |
| AMEX60DD037770 | TIMM8A |
| AMEX60DDU001029719 | AMEX60DDU001029719 |
| AMEX60DD033971 | PNRC1 |
| AMEX60DD052707 | BNIP3 |
| AMEX60DDU001035278 | AMEX60DDU001035278 |
| AMEX60DD005040 | CCND1 |
| AMEX60DD012993 | LOC115078351[nr]\|PLOD3[hs] |
| AMEX60DD033035 | LOC109685637[nr]\|ITSN2[hs] |
| AMEX60DDU001027592 | AMEX60DDU001027592 |
| AMEX60DDU001019490 | AMEX60DDU001019490 |
| AMEX60DD023362 | COPG1 |
| AMEX60DDU001022779 | PARPI_0033944[nr] |
| AMEX60DDU001028138 | VMD2[nr] |
| AMEX60DD053025 | CGPICR_007756[nr]\|SLK[hs] |
| AMEX60DDU001022262 | AMEX60DDU001022262 |
| AMEX60DDU001041661 | LOC115460730[nr]\|LOC340211[hs] |
| AMEX60DDU001038386 | AMEX60DDU001038386 |
| AMEX60DD048589 | LOC109141055[nr] |
| AMEX60DD054573 | AMEX60DD054573 |
| AMEX60DDU001040296 | AMEX60DDU001040296 |
| AMEX60DDU001020491 | AMEX60DDU001020491 |
| AMEX60DDU001025065 | AMEX60DDU001025065 |
| AMEX60DDU001034251 | AMEX60DDU001034251 |
| AMEX60DD056430 | LOC104620694[nr] |
| AMEX60DDU001027858 | AMEX60DDU001027858 |
| AMEX60DDU001021006 | AMEX60DDU001021006 |
| AMEX60DD009947 | ITGA3 |
| AMEX60DDU001012058 | AMEX60DDU001012058 |
| AMEX60DD003327 | AB205_0081210[nr]\|IDH2[hs] |
| AMEX60DD016790 | SEMA4A |

| | |
|---|---|
| AMEX60DD032654 | AB205_0063510[nr] |
| AMEX60DD000148 | GNB1L |
| AMEX60DDU001031013 | LOC106731856[nr] |
| AMEX60DDU001014526 | AMEX60DDU001014526 |
| AMEX60DDU001004253 | AMEX60DDU001004253 |
| AMEX60DDU001038219 | AMEX60DDU001038219 |
| AMEX60DDU001012539 | AMEX60DDU001012539 |
| AMEX60DDU001014013 | AMEX60DDU001014013 |
| AMEX60DDU001037984 | AMEX60DDU001037984 |
| AMEX60DDU001006579 | AMEX60DDU001006579 |
| AMEX60DDU001009245 | LOC112547415[nr] |
| AMEX60DD050113 | AMEX60DD050113 |
| AMEX60DDU001000738 | NELFCD |
| AMEX60DDU001005744 | AMEX60DDU001005744 |
| AMEX60DD004470 | LOC115469672[nr]\|MUC2[hs] |
| AMEX60DDU001010930 | AMEX60DDU001010930 |
| AMEX60DDU001031335 | AMEX60DDU001031335 |
| AMEX60DDU001007307 | AMEX60DDU001007307 |
| AMEX60DDU001035335 | AMEX60DDU001035335 |
| AMEX60DDU001024883 | AMEX60DDU001024883 |
| AMEX60DDU001009280 | AMEX60DDU001009280 |
| AMEX60DD048235 | AMEX60DD048235 |
| AMEX60DD004743 | RRAS2 |
| AMEX60DDU001023311 | GSKIP[nr] |
| AMEX60DDU001002027 | AMEX60DDU001002027 |
| AMEX60DD006396 | ARMC10 |
| AMEX60DDU001012392 | AMEX60DDU001012392 |
| AMEX60DD038217 | ANKRD12 |
| AMEX60DD023029 | PRDM9 |
| AMEX60DDU001033972 | AMEX60DDU001033972 |
| AMEX60DD050604 | AMEX60DD050604 |
| AMEX60DDU001009633 | LOC114593837[nr] |
| AMEX60DDU001028724 | DPX16_12726[nr] |
| AMEX60DDU001029053 | AMEX60DDU001029053 |
| AMEX60DD042565 | AMEX60DD042565 |
| AMEX60DDU001012068 | AMEX60DDU001012068 |
| AMEX60DDU001026600 | LOC112547415[nr] |
| AMEX60DDU001033036 | AMEX60DDU001033036 |
| AMEX60DD015174 | LOC115178447[nr]\|RBM8A[hs] |
| AMEX60DDU001007390 | AMEX60DDU001007390 |
| AMEX60DD024792 | AMEX60DD024792 |
| AMEX60DD029445 | AMEX60DD029445 |
| AMEX60DD039637 | AMEX60DD039637 |
| AMEX60DD044765 | AMEX60DD044765 |
| AMEX60DDU001015369 | LOC115100255[nr] |

| | |
|---|---|
| AMEX60DD035025 | AMEX60DD035025 |
| AMEX60DDU001029760 | AMEX60DDU001029760 |
| AMEX60DD055771 | KCNH7 |
| AMEX60DDU001035035 | AMEX60DDU001035035 |
| AMEX60DD011154 | C-FOS[nr]\|FOS[hs] |
| AMEX60DDU001032415 | AMEX60DDU001032415 |
| AMEX60DDU001010505 | CCDC57[nr] |
| AMEX60DD051451 | AMEX60DD051451 |
| AMEX60DDU001011861 | AMEX60DDU001011861 |
| AMEX60DDU001026923 | AMEX60DDU001026923 |
| AMEX60DDU001008313 | AMEX60DDU001008313 |
| AMEX60DD000891 | PITPNB |
| AMEX60DDU001006752 | AMEX60DDU001006752 |
| AMEX60DDU001028336 | LOC103772829[nr] |
| AMEX60DD010767 | CCHCR1 |
| AMEX60DD049067 | COG3 |
| AMEX60DD001211 | CIAO1 |
| AMEX60DDU001040475 | LOC104623206[nr] |
| AMEX60DD000859 | CRYBB1[hs] |
| AMEX60DD010957 | AMEX60DD010957 |
| AMEX60DDU001026713 | AMEX60DDU001026713 |
| AMEX60DD005304 | DDB2[nr] |
| AMEX60DD015372 | CMTM3 |
| AMEX60DD014858 | DPM3 |
| AMEX60DDU001003176 | AMEX60DDU001003176 |
| AMEX60DDU001023633 | AMEX60DDU001023633 |
| AMEX60DD030140 | SLC6A7 |
| AMEX60DDU001040094 | AMEX60DDU001040094 |
| AMEX60DD000507 | COX6A1[hs] |
| AMEX60DD041965 | PRKAA1 |
| AMEX60DD012239 | AMEX60DD012239 |
| AMEX60DDU001029351 | LOC103788024[nr] |
| AMEX60DDU001023102 | LOC113744796[nr] |
| AMEX60DDU001031215 | LOC106732794[nr] |
| AMEX60DDU001023094 | AMEX60DDU001023094 |
| AMEX60DDU001039388 | AMEX60DDU001039388 |
| AMEX60DDU001010909 | AMEX60DDU001010909 |
| AMEX60DDU001023988 | AMEX60DDU001023988 |
| AMEX60DD009623 | LOC114024099[nr]\|ZNF71[hs] |
| AMEX60DDU001038726 | AMEX60DDU001038726 |
| AMEX60DD005278 | AMBRA1 |
| AMEX60DD035742 | AMEX60DD035742 |
| AMEX60DDU001013798 | AMEX60DDU001013798 |
| AMEX60DD013453 | E1301_TTI023775[nr]\|LOC100130764[hs] |
| AMEX60DDU001041154 | AMEX60DDU001041154 |

| | |
|---|---|
| AMEX60DDU001038610 | UY3_18610[nr] |
| AMEX60DDU001034076 | AMEX60DDU001034076 |
| AMEX60DDU001024912 | AMEX60DDU001024912 |
| AMEX60DD040068 | NECAB1[nr] |
| AMEX60DDU001002750 | AMEX60DDU001002750 |
| AMEX60DDU001039523 | AMEX60DDU001039523 |
| AMEX60DD028589 | ROHU_000530[nr] |
| AMEX60DD037096 | AMOT |
| AMEX60DDU001028071 | AMEX60DDU001028071 |
| AMEX60DDU001029954 | LOC112547415[nr] |
| AMEX60DD027662 | AMEX60DD027662 |
| AMEX60DDU001021728 | AMEX60DDU001021728 |
| AMEX60DD046650 | AMEX60DD046650 |
| AMEX60DD043420 | NDUFB6 |
| AMEX60DDU001016020 | IP6K3[nr] |
| AMEX60DD022491 | LOC107116286[nr]\|VWDE[hs] |
| AMEX60DDU001021414 | AMEX60DDU001021414 |
| AMEX60DD010137 | CCR7 |
| AMEX60DD051885 | LOC108703061[nr] |
| AMEX60DDU001005224 | LOC110161237[nr] |
| AMEX60DD019389 | ATG4C |
| AMEX60DDU001037958 | AMEX60DDU001037958 |
| AMEX60DDU001029486 | AMEX60DDU001029486 |
| AMEX60DDU001021234 | AMEX60DDU001021234 |
| AMEX60DD043381 | HAUS6 |
| AMEX60DD052458 | EGR2[nr] |
| AMEX60DDU001012276 | LOC109111278[nr] |
| AMEX60DD026902 | AMEX60DD026902 |
| AMEX60DD045562 | SCFD2 |
| AMEX60DD045203 | TMA16[nr] |
| AMEX60DD051431 | AMEX60DD051431 |
| AMEX60DD028371 | BAYA_0487[nr]\|PPP4C[hs] |
| AMEX60DD021816 | AMEX60DD021816 |
| AMEX60DD054941 | AMEX60DD054941 |
| AMEX60DDU001041945 | AMEX60DDU001041945 |
| AMEX60DD007678 | LOC115472519[nr] |
| AMEX60DD056004 | LOC115472519[nr] |
| AMEX60DDU001002759 | LOC106733090[nr] |
| AMEX60DDU001019267 | AMEX60DDU001019267 |
| AMEX60DD049647 | CREBZF |
| AMEX60DD006445 | PARVG |
| AMEX60DDU001005788 | DPX16_23792[nr] |
| AMEX60DDU001030699 | AMEX60DDU001030699 |
| AMEX60DD006866 | LOC115542515[nr]\|GTF2IRD2[hs] |
| AMEX60DDU001012349 | AMEX60DDU001012349 |

| | |
| --- | --- |
| AMEX60DDU001041022 | XELAEV_18010935MG[nr] |
| AMEX60DDU001001060 | IP6K3[nr] |
| AMEX60DDU001000655 | PEG10[hs] |
| AMEX60DDU001019282 | AMEX60DDU001019282 |
| AMEX60DD043614 | LOC115094265[nr] |
| AMEX60DDU001003351 | AMEX60DDU001003351 |
| AMEX60DDU001004009 | AMEX60DDU001004009 |
| AMEX60DD002563 | ASH2L |
| AMEX60DDU001018219 | D9C73_028124[nr] |
| AMEX60DD030824 | RNF157 |
| AMEX60DD050120 | AMEX60DD050120 |
| AMEX60DD053842 | AMEX60DD053842 |
| AMEX60DDU001030294 | AMEX60DDU001030294 |
| AMEX60DDU001023170 | EPHB4 |
| AMEX60DDU001031617 | VMD2[nr] |
| AMEX60DDU001011255 | AMEX60DDU001011255 |
| AMEX60DD026307 | AMEX60DD026307 |
| AMEX60DDU001030100 | AMEX60DDU001030100 |
| AMEX60DD025533 | AMEX60DD025533 |
| AMEX60DDU001000068 | AMEX60DDU001000068 |
| AMEX60DD038091 | YAE1 |
| AMEX60DDU001041136 | AMEX60DDU001041136 |
| AMEX60DDU001011429 | LOC113052382[nr]\|ERV3-2[hs] |
| AMEX60DDU001038806 | AMEX60DDU001038806 |
| AMEX60DD016471 | AMEX60DD016471 |
| AMEX60DDU001024910 | LOC115088534[nr]\|HARBI1[hs] |
| AMEX60DDU001033213 | AMEX60DDU001033213 |
| AMEX60DDU001012493 | AMEX60DDU001012493 |
| AMEX60DDU001033083 | LOC102461666[nr] |
| AMEX60DDU001007667 | AMEX60DDU001007667 |
| AMEX60DD017067 | CDK10 |
| AMEX60DDU001016118 | LOC114595149[nr] |
| AMEX60DDU001037214 | AMEX60DDU001037214 |
| AMEX60DD018785 | AMEX60DD018785 |
| AMEX60DD003480 | DPX16_22564[nr] |
| AMEX60DDU001008005 | PARPI_0027357[nr] |
| AMEX60DD000882 | AMEX60DD000882 |
| AMEX60DD030732 | AMEX60DD030732 |
| AMEX60DD039680 | AMEX60DD039680 |
| AMEX60DDU001009129 | DPX16_22564[nr] |
| AMEX60DDU001029894 | AMEX60DDU001029894 |
| AMEX60DDU001021925 | LOC112546943[nr] |
| AMEX60DD021167 | AMZ1 |
| AMEX60DD046446 | LOC102461666[nr] |
| AMEX60DD034697 | AMEX60DD034697 |

| | |
|---|---|
| AMEX60DDU001023895 | AMEX60DDU001023895 |
| AMEX60DDU001039139 | AMEX60DDU001039139 |
| AMEX60DD038177 | LIMD1 |
| AMEX60DDU001027090 | AMEX60DDU001027090 |
| AMEX60DDU001033455 | AMEX60DDU001033455 |
| AMEX60DDU001027639 | AMEX60DDU001027639 |
| AMEX60DDU001036719 | POL[nr] |
| AMEX60DD000539 | PRKAB1 |
| AMEX60DDU001037486 | LOC102202539[nr] |
| AMEX60DDU001031167 | AMEX60DDU001031167 |
| AMEX60DDU001025722 | AMEX60DDU001025722 |
| AMEX60DDU001006698 | AMEX60DDU001006698 |
| AMEX60DDU001023076 | AMEX60DDU001023076 |
| AMEX60DD052516 | FAS |
| AMEX60DDU001036289 | AMEX60DDU001036289 |
| AMEX60DDU001015700 | AMEX60DDU001015700 |
| AMEX60DDU001021865 | AMEX60DDU001021865 |
| AMEX60DD030106 | CCDC69 |
| AMEX60DDU001008476 | LOC112547415[nr] |
| AMEX60DD021251 | REXO5[nr] |
| AMEX60DDU001039053 | AMEX60DDU001039053 |
| AMEX60DD027629 | TTPAL |
| AMEX60DDU001037082 | AMEX60DDU001037082 |
| AMEX60DDU001026723 | AMEX60DDU001026723 |
| AMEX60DDU001026189 | AMEX60DDU001026189 |
| AMEX60DD019355 | AK4.S[nr] |
| AMEX60DD009567 | LOC102351696[nr]\|LOC100130764[hs] |
| AMEX60DDU001023300 | AMEX60DDU001023300 |
| AMEX60DDU001018023 | AMEX60DDU001018023 |
| AMEX60DD016432 | LOC108697982[nr] |
| AMEX60DDU001017339 | AMEX60DDU001017339 |
| AMEX60DDU001017408 | VMD2[nr] |
| AMEX60DDU001041113 | AMEX60DDU001041113 |
| AMEX60DD017435 | LOC102361187[nr] |
| AMEX60DD010597 | LOC114645567[nr] |
| AMEX60DD005608 | AMEX60DD005608 |
| AMEX60DD048048 | AMEX60DD048048 |
| AMEX60DD035026 | AMEX60DD035026 |
| AMEX60DDU001029317 | AMEX60DDU001029317 |
| AMEX60DDU001026744 | AMEX60DDU001026744 |
| AMEX60DDU001012092 | AMEX60DDU001012092 |
| AMEX60DD024907 | LOC115083636[nr]\|ZNF208[hs] |
| AMEX60DD012307 | LOC115120546[nr] |
| AMEX60DDU001022321 | LOC106578354[nr] |
| AMEX60DD050664 | QSOX2 |

| | |
|---|---|
| AMEX60DD036086 | SMYD2[nr] |
| AMEX60DDU001024650 | AMEX60DDU001024650 |
| AMEX60DDU001012998 | AMEX60DDU001012998 |
| AMEX60DDU001015335 | AMEX60DDU001015335 |
| AMEX60DDU001007212 | AMEX60DDU001007212 |
| AMEX60DD019607 | GPX7[nr] |
| AMEX60DD028850 | AMEX60DD028850 |
| AMEX60DDU001015819 | AMEX60DDU001015819 |
| AMEX60DD015043 | CREB3L4 |
| AMEX60DD033094 | AMEX60DD033094 |
| AMEX60DD020151 | AMEX60DD020151 |
| AMEX60DD012642 | CHRNE[nr]\|CHRNG[hs] |
| AMEX60DD053296 | AMEX60DD053296 |
| AMEX60DDU001004669 | AMEX60DDU001004669 |
| AMEX60DDU001024798 | LOC102461666[nr] |
| AMEX60DDU001038336 | AMEX60DDU001038336 |
| AMEX60DD045141 | PDGFC |
| AMEX60DD018180 | LOC115099991[nr] |
| AMEX60DDU001041221 | LOC115090287[nr] |
| AMEX60DDU001029823 | AMEX60DDU001029823 |
| AMEX60DDU001026844 | AMEX60DDU001026844 |
| AMEX60DDU001037364 | AMEX60DDU001037364 |
| AMEX60DDU001004034 | LOC112547415[nr] |
| AMEX60DD004908 | ELP4 |
| AMEX60DD033509 | BTBD2 |
| AMEX60DDU001022804 | AMEX60DDU001022804 |
| AMEX60DD032010 | KANK2 |
| AMEX60DDU001025105 | LOC106705729[nr] |
| AMEX60DD019528 | AMEX60DD019528 |
| AMEX60DD022053 | AMEX60DD022053 |
| AMEX60DDU001015671 | AMEX60DDU001015671 |
| AMEX60DD047608 | AMEX60DD047608 |
| AMEX60DDU001003682 | AMEX60DDU001003682 |
| AMEX60DDU001001533 | AMEX60DDU001001533 |
| AMEX60DDU001037234 | AMEX60DDU001037234 |
| AMEX60DDU001040467 | AMEX60DDU001040467 |
| AMEX60DD015310 | AMEX60DD015310 |
| AMEX60DDU001025016 | LOC108717417[nr] |
| AMEX60DD055846 | LOC115474409[nr]\|ARL6IP6[hs] |
| AMEX60DD006183 | LYPLA2 |
| AMEX60DDU001034190 | AMEX60DDU001034190 |
| AMEX60DD012614 | BBIP1[nr] |
| AMEX60DDU001023776 | AMEX60DDU001023776 |
| AMEX60DDU001036816 | AMEX60DDU001036816 |
| AMEX60DD009597 | AMEX60DD009597 |

| | |
|---|---|
| AMEX60DDU001033288 | AMEX60DDU001033288 |
| AMEX60DD009101 | ATP2B2[hs] |
| AMEX60DD023746 | LOC109681666[nr] |
| AMEX60DD037703 | CIB84_005488[nr]\|DIAPH2[hs] |
| AMEX60DDU001015837 | AMEX60DDU001015837 |
| AMEX60DD049280 | POMP |
| AMEX60DDU001040532 | AMEX60DDU001040532 |
| AMEX60DD055197 | NEMP2 |
| AMEX60DD014933 | LOC106049835[nr]\|SELENBP1[hs] |
| AMEX60DDU001041743 | AMEX60DDU001041743 |
| AMEX60DD050478 | ADAMTS13 |
| AMEX60DD003416 | DR999_PMT13145[nr]\|CLN6[hs] |
| AMEX60DD014765 | AMEX60DD014765 |
| AMEX60DDU001007383 | AMEX60DDU001007383 |
| AMEX60DDU001013247 | AMEX60DDU001013247 |
| AMEX60DD002506 | LOC105357518[nr] |
| AMEX60DDU001010492 | AMEX60DDU001010492 |
| AMEX60DD025118 | SF3B2 |
| AMEX60DD023695 | AMEX60DD023695 |
| AMEX60DD009810 | RUNDC1 |
| AMEX60DDU001033030 | ROHU_007132[nr]\|RNASEH1[hs] |
| AMEX60DDU001036578 | AMEX60DDU001036578 |
| AMEX60DDU001040233 | AMEX60DDU001040233 |
| AMEX60DDU001012608 | AMEX60DDU001012608 |
| AMEX60DDU001032349 | AMEX60DDU001032349 |
| AMEX60DDU001039415 | AMEX60DDU001039415 |
| AMEX60DD039738 | AMEX60DD039738 |
| AMEX60DD044968 | ANAPC10 |
| AMEX60DDU001028944 | AMEX60DDU001028944 |
| AMEX60DD008083 | AMEX60DD008083 |
| AMEX60DDU001002059 | AMEX60DDU001002059 |
| AMEX60DD050036 | TRPM2 |
| AMEX60DDU001003117 | AMEX60DDU001003117 |
| AMEX60DDU001034722 | AMEX60DDU001034722 |
| AMEX60DD007796 | AMEX60DD007796 |
| AMEX60DDU001006919 | HGFAC[nr] |
| AMEX60DD025038 | DRAP1[nr] |
| AMEX60DDU001029374 | AMEX60DDU001029374 |
| AMEX60DD033272 | TAF1B |
| AMEX60DD047227 | MCG22181[nr]\|MORC3[hs] |
| AMEX60DD001761 | GOLIM4 |
| AMEX60DD034849 | DR999_PMT07954[nr]\|MAP3K5[hs] |
| AMEX60DD017598 | NUDT19 |
| AMEX60DDU001031191 | AMEX60DDU001031191 |
| AMEX60DDU001014294 | AMEX60DDU001014294 |

| | |
| --- | --- |
| AMEX60DD041276 | AMEX60DD041276 |
| AMEX60DDU001027599 | LOC113037671[nr] |
| AMEX60DDU001009803 | AMEX60DDU001009803 |
| AMEX60DD039458 | ENOSF1[nr] |
| AMEX60DD010414 | LOC109396274[nr] |
| AMEX60DDU001016631 | AMEX60DDU001016631 |
| AMEX60DDU001002299 | AMEX60DDU001002299 |
| AMEX60DDU001000629 | AMEX60DDU001000629 |
| AMEX60DDU001018148 | AMEX60DDU001018148 |
| AMEX60DDU001038161 | AMEX60DDU001038161 |
| AMEX60DDU001040378 | LOC115076489[nr] |
| AMEX60DD011968 | AMEX60DD011968 |
| AMEX60DDU001035387 | AMEX60DDU001035387 |
| AMEX60DD056528 | AMEX60DD056528 |
| AMEX60DDU001033898 | AMEX60DDU001033898 |
| AMEX60DDU001019808 | AMEX60DDU001019808 |
| AMEX60DD022634 | LOC115426258[nr]\|HARBI1[hs] |
| AMEX60DDU001036118 | AMEX60DDU001036118 |
| AMEX60DD044290 | AMEX60DD044290 |
| AMEX60DDU001038176 | AMEX60DDU001038176 |
| AMEX60DDU001001135 | DPX16_23792[nr]\|ENV[hs] |
| AMEX60DDU001013309 | AMEX60DDU001013309 |
| AMEX60DD045982 | HTT |
| AMEX60DDU001037149 | AMEX60DDU001037149 |
| AMEX60DDU001001540 | AMEX60DDU001001540 |
| AMEX60DDU001028120 | AMEX60DDU001028120 |
| AMEX60DDU001036618 | AMEX60DDU001036618 |
| AMEX60DD010257 | PIP4K2B |
| AMEX60DDU001005030 | AMEX60DDU001005030 |
| AMEX60DDU001017612 | AMEX60DDU001017612 |
| AMEX60DDU001007545 | D9C73_028464[nr] |
| AMEX60DDU001007883 | AMEX60DDU001007883 |
| AMEX60DD036386 | AMEX60DD036386 |
| AMEX60DDU001016393 | AMEX60DDU001016393 |
| AMEX60DDU001001306 | AMEX60DDU001001306 |
| AMEX60DDU001004717 | LOC115825445[nr] |
| AMEX60DDU001041806 | AMEX60DDU001041806 |
| AMEX60DD002116 | LOC115082692[nr] |
| AMEX60DD023246 | AMEX60DD023246 |
| AMEX60DD011441 | LOC115080906[nr] |
| AMEX60DDU001034647 | AMEX60DDU001034647 |
| AMEX60DDU001037637 | LOC112846876[nr] |
| AMEX60DDU001039819 | AMEX60DDU001039819 |
| AMEX60DD053622 | LOC115422500[nr]\|HARBI1[hs] |
| AMEX60DDU001001509 | LOC102461666[nr] |

| | |
|---|---|
| AMEX60DD014116 | LOC102461666[nr] |
| AMEX60DD016207 | LOC102461666[nr] |
| AMEX60DDU001004132 | AMEX60DDU001004132 |
| AMEX60DD055855 | AMEX60DD055855 |
| AMEX60DDU001004187 | AMEX60DDU001004187 |
| AMEX60DD056440 | LOC108803380[nr]\|ZNF268[hs] |
| AMEX60DD026576 | AMEX60DD026576 |
| AMEX60DD046865 | AMEX60DD046865 |
| AMEX60DDU001029067 | AMEX60DDU001029067 |
| AMEX60DDU001015631 | AMEX60DDU001015631 |
| AMEX60DD029275 | CBY1 |
| AMEX60DD003163 | LOC115099084[nr]\|RTP3[hs] |
| AMEX60DDU001007713 | AMEX60DDU001007713 |
| AMEX60DDU001036218 | AMEX60DDU001036218 |
| AMEX60DD021621 | SHH |
| AMEX60DD014490 | AMEX60DD014490 |
| AMEX60DDU001032220 | AMEX60DDU001032220 |
| AMEX60DDU001020365 | LOC108717559[nr] |
| AMEX60DD008996 | PIGR |
| AMEX60DD046713 | NPM1.L[nr] |
| AMEX60DDU001025807 | AMEX60DDU001025807 |
| AMEX60DD018358 | AMEX60DD018358 |
| AMEX60DD022991 | AMEX60DD022991 |
| AMEX60DD030690 | AMEX60DD030690 |
| AMEX60DDU001022280 | LOC114061373[nr]\|TNKS[hs] |
| AMEX60DD014062 | LOC115480227[nr]\|ENC1[hs] |
| AMEX60DD025500 | LOC114588196[nr]\|SEPHS2[hs] |
| AMEX60DD049109 | VWA8 |
| AMEX60DDU001006906 | AMEX60DDU001006906 |
| AMEX60DD028884 | LOC102361187[nr] |
| AMEX60DDU001006266 | LOC110369227[nr] |
| AMEX60DD045257 | AMEX60DD045257 |
| AMEX60DD034987 | AMEX60DD034987 |
| AMEX60DD014146 | AMEX60DD014146 |
| AMEX60DD043856 | MRPS18C |
| AMEX60DD035055 | GALM |
| AMEX60DDU001022418 | IP6K3[nr] |
| AMEX60DD056470 | AMEX60DD056470 |
| AMEX60DD052315 | LOC112547415[nr] |
| AMEX60DDU001032671 | AMEX60DDU001032671 |
| AMEX60DD020194 | AMEX60DD020194 |
| AMEX60DD054304 | AMEX60DD054304 |
| AMEX60DD015800 | LOC114030796[nr]\|ZNF157[hs] |
| AMEX60DDU001025954 | AMEX60DDU001025954 |
| AMEX60DDU001003939 | LOC102352108[nr] |

| | |
|---|---|
| AMEX60DD022543 | AMEX60DD022543 |
| AMEX60DDU001013399 | AMEX60DDU001013399 |
| AMEX60DDU001017236 | AMEX60DDU001017236 |
| AMEX60DD011523 | AMEX60DD011523 |
| AMEX60DDU001008353 | AMEX60DDU001008353 |
| AMEX60DD029651 | AMEX60DD029651 |
| AMEX60DD002224 | ATG4B |
| AMEX60DDU001009161 | AMEX60DDU001009161 |
| AMEX60DDU001013261 | LOC107983103[nr] |
| AMEX60DDU001006978 | AMEX60DDU001006978 |
| AMEX60DDU001039794 | AMEX60DDU001039794 |
| AMEX60DDU001007448 | AMEX60DDU001007448 |
| AMEX60DDU001032860 | AMEX60DDU001032860 |
| AMEX60DD043545 | COPS4 |
| AMEX60DDU001024739 | AMEX60DDU001024739 |
| AMEX60DD028786 | TCERG1 |
| AMEX60DDU001033174 | AMEX60DDU001033174 |
| AMEX60DD023698 | TMEM40 |
| AMEX60DDU001033228 | AMEX60DDU001033228 |
| AMEX60DD014085 | MPV17L2 |
| AMEX60DD041254 | AMEX60DD041254 |
| AMEX60DDU001039448 | AMEX60DDU001039448 |
| AMEX60DD037942 | LOC105357518[nr]\|CCR4[hs] |
| AMEX60DD056710 | LOC114789635[nr]\|ZNF585B[hs] |
| AMEX60DDU001010561 | LOC101166204[nr]\|LOC105373926[hs] |
| AMEX60DDU001015201 | AMEX60DDU001015201 |
| AMEX60DDU001041559 | TSC22D2 |
| AMEX60DD039657 | CEBPD |
| AMEX60DDU001022124 | AMEX60DDU001022124 |
| AMEX60DDU001009244 | LOC112547415[nr] |
| AMEX60DD014001 | AMEX60DD014001 |
| AMEX60DD021205 | MRM2 |
| AMEX60DD024188 | LOC115090486[nr]\|SLC38A3[hs] |
| AMEX60DD032891 | CRISP2[nr]\|CRISP3[hs] |
| AMEX60DDU001038144 | AMEX60DDU001038144 |
| AMEX60DD020388 | NTN3[nr]\|NTN1[hs] |
| AMEX60DDU001041854 | AMEX60DDU001041854 |
| AMEX60DD003636 | N337_12363[nr]\|MCEE[hs] |
| AMEX60DD013175 | AMEX60DD013175 |
| AMEX60DDU001033017 | AMEX60DDU001033017 |
| AMEX60DD003595 | GABPB1 |
| AMEX60DD033587 | ASRGL1 |
| AMEX60DDU001016444 | AMEX60DDU001016444 |
| AMEX60DDU001027561 | AMEX60DDU001027561 |
| AMEX60DD023862 | AMEX60DD023862 |

| | |
|---|---|
| AMEX60DD045324 | SPCS3 |
| AMEX60DDU001035514 | AMEX60DDU001035514 |
| AMEX60DD053030 | CFAP43 |
| AMEX60DDU001018904 | AMEX60DDU001018904 |
| AMEX60DD010764 | TCF19 |
| AMEX60DDU001010501 | AMEX60DDU001010501 |
| AMEX60DDU001031117 | AMEX60DDU001031117 |
| AMEX60DDU001037034 | AMEX60DDU001037034 |
| AMEX60DDU001003054 | AMEX60DDU001003054 |
| AMEX60DD025953 | SREBF1 |
| AMEX60DDU001004574 | LOC115077192[nr] |
| AMEX60DDU001003213 | AMEX60DDU001003213 |
| AMEX60DD033057 | LOC108698892[nr]\|ERV3-2[hs] |
| AMEX60DDU001021277 | AMEX60DDU001021277 |
| AMEX60DDU001018479 | AMEX60DDU001018479 |
| AMEX60DDU001014480 | LOC114021760[nr] |
| AMEX60DD026758 | C3AR1 |
| AMEX60DDU001008299 | AMEX60DDU001008299 |
| AMEX60DD055630 | BBS5 |
| AMEX60DDU001015202 | AMEX60DDU001015202 |
| AMEX60DD007171 | LOC115074915[nr] |
| AMEX60DD020020 | AMEX60DD020020 |
| AMEX60DD003959 | AMEX60DD003959 |
| AMEX60DD007080 | BRAF |
| AMEX60DD013467 | DIRAS1[nr]\|DIRAS2[hs] |
| AMEX60DD006575 | AMEX60DD006575 |
| AMEX60DDU001014275 | AMEX60DDU001014275 |
| AMEX60DDU001007625 | AMEX60DDU001007625 |
| AMEX60DD008308 | AAES_78486[nr]\|TAFA2[hs] |
| AMEX60DDU001002630 | PARPI_0030181[nr] |
| AMEX60DDU001010109 | AMEX60DDU001010109 |
| AMEX60DDU001023011 | VMD2[nr] |
| AMEX60DDU001008853 | AMEX60DDU001008853 |
| AMEX60DDU001017671 | AMEX60DDU001017671 |
| AMEX60DD037015 | LAS1L |
| AMEX60DDU001032802 | AMEX60DDU001032802 |
| AMEX60DDU001002663 | AMEX60DDU001002663 |
| AMEX60DDU001016563 | AMEX60DDU001016563 |
| AMEX60DD014643 | SEAAT5B[nr]\|SLC1A7[hs] |
| AMEX60DD025865 | LOC112112514[nr]\|RSPH10B[hs] |
| AMEX60DD000399 | AMEX60DD000399 |
| AMEX60DD007927 | LOC115098872[nr]\|DAPK1[hs] |
| AMEX60DDU001034813 | AMEX60DDU001034813 |
| AMEX60DDU001025528 | LOC112543511[nr] |
| AMEX60DD025853 | DAGLB |

| | |
|---|---|
| AMEX60DDU001020310 | AMEX60DDU001020310 |
| AMEX60DD005621 | TENT5B[nr] |
| AMEX60DDU001028459 | AMEX60DDU001028459 |
| AMEX60DDU001004191 | AMEX60DDU001004191 |
| AMEX60DD049310 | LOC104318292[nr]\|ATP8A2[hs] |
| AMEX60DD054339 | AMEX60DD054339 |
| AMEX60DDU001011249 | AMEX60DDU001011249 |
| AMEX60DD049313 | LOC101405884[nr]\|NUP58[hs] |
| AMEX60DDU001021996 | AMEX60DDU001021996 |
| AMEX60DD049655 | LOC115383145[nr] |
| AMEX60DDU001033412 | AMEX60DDU001033412 |
| AMEX60DDU001035909 | AMEX60DDU001035909 |
| AMEX60DD022133 | GTPBP10 |
| AMEX60DD032404 | AMEX60DD032404 |
| AMEX60DDU001039504 | LOC116037199[nr] |
| AMEX60DD045761 | LOC100336538[nr] |
| AMEX60DD004538 | AMEX60DD004538 |
| AMEX60DD054531 | NCBP3 |
| AMEX60DDU001030759 | AMEX60DDU001030759 |
| AMEX60DDU001005607 | LRFN4B[nr]\|RTL1[hs] |
| AMEX60DDU001027335 | AMEX60DDU001027335 |
| AMEX60DDU001008699 | AMEX60DDU001008699 |
| AMEX60DDU001025287 | LOC106524420[nr] |
| AMEX60DD024021 | ASZ78_017003[nr]\|RAF1[hs] |
| AMEX60DD052653 | CCNJ |
| AMEX60DD045021 | AMEX60DD045021 |
| AMEX60DDU001030357 | AMEX60DDU001030357 |
| AMEX60DDU001016638 | AMEX60DDU001016638 |
| AMEX60DDU001005773 | AMEX60DDU001005773 |
| AMEX60DD050188 | LOC102367929[nr]\|ZFP2[hs] |
| AMEX60DDU001010905 | AMEX60DDU001010905 |
| AMEX60DDU001020234 | LOC115088534[nr]\|HARBI1[hs] |
| AMEX60DD011551 | PLEKHG3 |
| AMEX60DDU001010328 | AMEX60DDU001010328 |
| AMEX60DD005923 | AB205_0087120[nr] |
| AMEX60DD009008 | SRGAP2 |
| AMEX60DDU001005840 | AMEX60DDU001005840 |
| AMEX60DD030946 | AMEX60DD030946 |
| AMEX60DDU001032899 | AMEX60DDU001032899 |
| AMEX60DDU001003268 | AMEX60DDU001003268 |
| AMEX60DDU001010130 | AMEX60DDU001010130 |
| AMEX60DDU001027992 | AMEX60DDU001027992 |
| AMEX60DD055523 | PRMT2 |
| AMEX60DD054259 | METTL27 |
| AMEX60DD035969 | THADA |

| | |
| --- | --- |
| AMEX60DD048674 | POGLUT2 |
| AMEX60DD055827 | GPD2 |
| AMEX60DDU001028932 | AMEX60DDU001028932 |
| AMEX60DD018697 | F13B |
| AMEX60DDU001012778 | AMEX60DDU001012778 |
| AMEX60DDU001019057 | AMEX60DDU001019057 |
| AMEX60DD050450 | AMEX60DD050450 |
| AMEX60DD006199 | LOC101952866[nr]\|NLRP1[hs] |
| AMEX60DDU001017134 | AMEX60DDU001017134 |
| AMEX60DDU001006449 | DPX16_12726[nr] |
| AMEX60DDU001022335 | AMEX60DDU001022335 |
| AMEX60DD045690 | NWD2 |
| AMEX60DDU001024064 | XELAEV_18010068MG[nr] |
| AMEX60DDU001026287 | AMEX60DDU001026287 |
| AMEX60DDU001023129 | E1301_TTI013099[nr] |
| AMEX60DDU001034284 | AMEX60DDU001034284 |
| AMEX60DD036790 | AMEX60DD036790 |
| AMEX60DDU001032729 | AMEX60DDU001032729 |
| AMEX60DD047263 | AMEX60DD047263 |
| AMEX60DDU001033443 | XELAEV_18023917MG[nr] |
| AMEX60DDU001012850 | AMEX60DDU001012850 |
| AMEX60DDU001038497 | AMEX60DDU001038497 |
| AMEX60DDU001016049 | AMEX60DDU001016049 |
| AMEX60DDU001027536 | LOC113100737[nr] |
| AMEX60DD050393 | NUP214 |
| AMEX60DDU001011604 | AMEX60DDU001011604 |
| AMEX60DD038519 | EOD39_5348[nr]\|RBM24[hs] |
| AMEX60DDU001035723 | LOC106732754[nr] |
| AMEX60DD001273 | C5H2ORF68[nr]\|C2ORF68[hs] |
| AMEX60DDU001037463 | PARPI_0014780[nr] |
| AMEX60DD018352 | VAMP4 |
| AMEX60DD032054 | MAN2B1 |
| AMEX60DDU001033612 | AMEX60DDU001033612 |
| AMEX60DDU001029091 | DNAH10[nr] |
| AMEX60DD030956 | XYLT2 |
| AMEX60DDU001018924 | LOC115090676[nr] |
| AMEX60DDU001040114 | UY3_09717[nr] |
| AMEX60DD056544 | LOC114789697[nr]\|ZNF551[hs] |
| AMEX60DD009806 | AMEX60DD009806 |
| AMEX60DDU001019639 | AMEX60DDU001019639 |
| AMEX60DDU001013594 | LOC108282087[nr]\|NPEPPS[hs] |
| AMEX60DDU001007956 | LOC115082302[nr] |
| AMEX60DD048986 | LOC102358164[nr]\|RAB33B[hs] |
| AMEX60DD031527 | LOC115080461[nr]\|ZNF551[hs] |
| AMEX60DD024829 | AMEX60DD024829 |

| | |
| --- | --- |
| AMEX60DDU001005989 | AMEX60DDU001005989 |
| AMEX60DD051848 | AMEX60DD051848 |
| AMEX60DD009324 | LOC340211[hs] |
| AMEX60DD011703 | LOC111922776[nr] |
| AMEX60DDU001001536 | AMEX60DDU001001536 |
| AMEX60DD004119 | FBXO22 |
| AMEX60DD043519 | ADGRL3 |
| AMEX60DDU001040510 | AMEX60DDU001040510 |
| AMEX60DDU001007931 | AMEX60DDU001007931 |
| AMEX60DD011468 | ISCA2 |
| AMEX60DD014742 | CTSK |
| AMEX60DDU001027583 | AMEX60DDU001027583 |
| AMEX60DD011994 | LOC109200410[nr]\|LOC105373926[hs] |
| AMEX60DD036907 | LOC115130639[nr] |
| AMEX60DDU001034889 | LOC112547415[nr] |
| AMEX60DDU001027847 | AMEX60DDU001027847 |
| AMEX60DD029944 | LOC106492954[nr] |
| AMEX60DDU001034772 | AMEX60DDU001034772 |
| AMEX60DDU001014158 | LOC109099806[nr]\|HARBI1[hs] |
| AMEX60DDU001024130 | AMEX60DDU001024130 |
| AMEX60DDU001004945 | AMEX60DDU001004945 |
| AMEX60DDU001026661 | AMEX60DDU001026661 |
| AMEX60DD015993 | AMEX60DD015993 |
| AMEX60DD017082 | AMEX60DD017082 |
| AMEX60DD017159 | AMEX60DD017159 |
| AMEX60DD026129 | LOC111189734[nr]\|ZNF658B[hs] |
| AMEX60DDU001013125 | AMEX60DDU001013125 |
| AMEX60DD041462 | AMEX60DD041462 |
| AMEX60DD055299 | TFPI |
| AMEX60DDU001009800 | AMEX60DDU001009800 |
| AMEX60DDU001041143 | AMEX60DDU001041143 |
| AMEX60DD044689 | AMEX60DD044689 |
| AMEX60DDU001018608 | AMEX60DDU001018608 |
| AMEX60DD040765 | LOC115340260[nr]\|DST[hs] |
| AMEX60DD001067 | MED13L |
| AMEX60DDU001034144 | AMEX60DDU001034144 |
| AMEX60DDU001035714 | AMEX60DDU001035714 |
| AMEX60DD005782 | SRRM1[nr] |
| AMEX60DDU001029711 | AMEX60DDU001029711 |
| AMEX60DD027121 | AMEX60DD027121 |
| AMEX60DD043669 | AMEX60DD043669 |
| AMEX60DD034587 | LOC115647269[nr]\|ZNF10[hs] |
| AMEX60DDU001008462 | LOC112547415[nr] |
| AMEX60DD037228 | NKAP |
| AMEX60DD024444 | SELENOW1[nr]\|SELENOW[hs] |

| | |
|---|---|
| AMEX60DDU001020290 | AMEX60DDU001020290 |
| AMEX60DDU001020500 | LOC114865611[nr] |
| AMEX60DDU001029003 | LOC104622168[nr]\|TBC1D8[hs] |
| AMEX60DDU001001481 | AMEX60DDU001001481 |
| AMEX60DDU001026964 | AMEX60DDU001026964 |
| AMEX60DD043624 | LOC115094265[nr]\|ZNF282[hs] |
| AMEX60DDU001000959 | AMEX60DDU001000959 |
| AMEX60DDU001036794 | LOC115825445[nr] |
| AMEX60DD030769 | MGAT5B |
| AMEX60DDU001037109 | AMEX60DDU001037109 |
| AMEX60DD008239 | N6AMT1 |
| AMEX60DDU001004887 | LOC112545658[nr] |
| AMEX60DD017593 | UBE2M |
| AMEX60DDU001023368 | LOC108785838[nr] |
| AMEX60DDU001008061 | AMEX60DDU001008061 |
| AMEX60DDU001001545 | AMEX60DDU001001545 |
| AMEX60DD017305 | DKKL1 |
| AMEX60DD035368 | USP34 |
| AMEX60DD028290 | PYCARD[nr]\|MEFV[hs] |
| AMEX60DD039751 | BPNT2 |
| AMEX60DDU001021521 | AMEX60DDU001021521 |
| AMEX60DDU001038782 | AMEX60DDU001038782 |
| AMEX60DDU001002797 | AMEX60DDU001002797 |
| AMEX60DD056329 | GMPPA |
| AMEX60DD008861 | AP4B1 |
| AMEX60DDU001023400 | AMEX60DDU001023400 |
| AMEX60DDU001020062 | AMEX60DDU001020062 |
| AMEX60DD039113 | EEF1B2[nr] |
| AMEX60DD044473 | AMEX60DD044473 |
| AMEX60DDU001029460 | LOC113748120[nr] |
| AMEX60DD021072 | LOC108785582[nr] |
| AMEX60DDU001006869 | AMEX60DDU001006869 |
| AMEX60DD054517 | LYRM9 |
| AMEX60DDU001028293 | AMEX60DDU001028293 |
| AMEX60DDU001040658 | AMEX60DDU001040658 |
| AMEX60DD006861 | DENND5B |
| AMEX60DDU001014911 | AMEX60DDU001014911 |
| AMEX60DDU001004232 | AMEX60DDU001004232 |
| AMEX60DD035588 | PNO1 |
| AMEX60DDU001025348 | AMEX60DDU001025348 |
| AMEX60DDU001011439 | Y1Q_0009260[nr]\|TMEM161B[hs] |
| AMEX60DD052898 | LOC115459068[nr]\|DPCD[hs] |
| AMEX60DDU001025662 | AMEX60DDU001025662 |
| AMEX60DDU001027130 | AMEX60DDU001027130 |
| AMEX60DD034466 | LOC104048334[nr] |

| | |
|---|---|
| AMEX60DD031773 | LOC103768315[nr]\|SLC27A1[hs] |
| AMEX60DD052199 | AMEX60DD052199 |
| AMEX60DD039196 | MBP.L[nr]\|MBP[hs] |
| AMEX60DD003314 | LOC115459871[nr]\|ANPEP[hs] |
| AMEX60DD021168 | E2I00_001173[nr]\|YBX1[hs] |
| AMEX60DD007405 | EEA1 |
| AMEX60DD056647 | LOC114789697[nr] |
| AMEX60DD003702 | BCL2L10[nr] |
| AMEX60DD003052 | PHB2 |
| AMEX60DDU001002479 | SNX7 |
| AMEX60DDU001025293 | AMEX60DDU001025293 |
| AMEX60DDU001041288 | LOC101164028[nr]\|PIF1[hs] |
| AMEX60DDU001013923 | MICOS10 |
| AMEX60DDU001014557 | VMD2[nr] |
| AMEX60DDU001014948 | AMEX60DDU001014948 |
| AMEX60DD034447 | GGPS1 |
| AMEX60DD009554 | GMPR2[nr] |
| AMEX60DD030451 | TXN2.L[nr]\|TXN2[hs] |
| AMEX60DD051675 | MICU1.S[nr]\|MICU1[hs] |
| AMEX60DD000731 | SART3[nr] |
| AMEX60DD001699 | AMEX60DD001699 |
| AMEX60DD008097 | NET1 |
| AMEX60DDU001006973 | AMEX60DDU001006973 |
| AMEX60DD020214 | LOC114595135[nr]\|ZNF268[hs] |
| AMEX60DDU001032540 | PARPI_0022642[nr] |
| AMEX60DD026786 | EIF2B2[nr] |
| AMEX60DD011572 | MIA2 |
| AMEX60DD022741 | GASK1A[nr]\|HCG_2039481[hs] |
| AMEX60DDU001041234 | AMEX60DDU001041234 |
| AMEX60DDU001025747 | LOC102444972[nr] |
| AMEX60DD053840 | RNF26 |
| AMEX60DDU001037755 | AMEX60DDU001037755 |
| AMEX60DD027127 | AMEX60DD027127 |
| AMEX60DD028280 | FBXL19 |
| AMEX60DDU001021916 | LOC115396492[nr] |
| AMEX60DDU001024315 | AMEX60DDU001024315 |
| AMEX60DDU001000477 | LOC115472519[nr] |
| AMEX60DD004825 | USP47 |
| AMEX60DDU001018633 | AMEX60DDU001018633 |
| AMEX60DDU001029838 | AMEX60DDU001029838 |
| AMEX60DD019218 | AMEX60DD019218 |
| AMEX60DDU001023939 | PARPI_0030662[nr] |
| AMEX60DD024752 | SIX5 |
| AMEX60DD011127 | AP5M1 |
| AMEX60DD038019 | FKBP9 |

| | |
|---|---|
| AMEX60DDU001024253 | AMEX60DDU001024253 |
| AMEX60DD023704 | CACNA1D |
| AMEX60DD036260 | AMEX60DD036260 |
| AMEX60DDU001005354 | LOC115077192[nr] |
| AMEX60DDU001040334 | AMEX60DDU001040334 |
| AMEX60DD033652 | AMEX60DD033652 |
| AMEX60DDU001024403 | AMEX60DDU001024403 |
| AMEX60DDU001019781 | AMEX60DDU001019781 |
| AMEX60DDU001000545 | AMEX60DDU001000545 |
| AMEX60DDU001011461 | AMEX60DDU001011461 |
| AMEX60DD048673 | TEX30 |
| AMEX60DDU001019902 | AMEX60DDU001019902 |
| AMEX60DD013972 | SUGP2 |
| AMEX60DD006480 | PPARA |
| AMEX60DDU001034756 | AMEX60DDU001034756 |
| AMEX60DDU001019463 | AMEX60DDU001019463 |
| AMEX60DD012363 | LOC115094349[nr] |
| AMEX60DDU001013111 | LOC112546943[nr] |
| AMEX60DDU001032474 | AMEX60DDU001032474 |
| AMEX60DDU001023801 | LOC107983909[nr] |
| AMEX60DD006800 | RHNO1 |
| AMEX60DDU001036059 | AMEX60DDU001036059 |
| AMEX60DD039026 | GALNT4 |
| AMEX60DD013765 | AMEX60DD013765 |
| AMEX60DDU001022055 | AMEX60DDU001022055 |
| AMEX60DDU001035435 | AMEX60DDU001035435 |
| AMEX60DD000651 | AMEX60DD000651 |
| AMEX60DDU001028249 | LOC108718530[nr]\|ERV3-2[hs] |
| AMEX60DDU001031065 | LOC107378481[nr] |
| AMEX60DD051768 | AMEX60DD051768 |
| AMEX60DD051752 | AMEX60DD051752 |
| AMEX60DDU001030207 | AMEX60DDU001030207 |
| AMEX60DDU001032156 | AMEX60DDU001032156 |
| AMEX60DDU001020499 | AMEX60DDU001020499 |
| AMEX60DDU001002868 | AMEX60DDU001002868 |
| AMEX60DDU001040264 | RTL1[hs] |
| AMEX60DDU001014586 | LOC102461666[nr] |
| AMEX60DDU001037562 | BBIP1[nr]\|KIAA1702[hs] |
| AMEX60DD029353 | AMEX60DD029353 |
| AMEX60DDU001025540 | AMEX60DDU001025540 |
| AMEX60DD027588 | AMEX60DD027588 |
| AMEX60DD047035 | AMEX60DD047035 |
| AMEX60DDU001025420 | Z043_124349[nr]\|ABI2[hs] |
| AMEX60DD016444 | LOC105947919[nr]\|ZNF595[hs] |
| AMEX60DDU001001023 | AMEX60DDU001001023 |

| | |
|---|---|
| AMEX60DD027810 | RNF44 |
| AMEX60DD037227 | AMEX60DD037227 |
| AMEX60DDU001031543 | AMEX60DDU001031543 |
| AMEX60DDU001007158 | AMEX60DDU001007158 |
| AMEX60DD024677 | AMEX60DD024677 |
| AMEX60DDU001030017 | AMEX60DDU001030017 |
| AMEX60DD035562 | PCMT1.L[nr]\|PCMT1[hs] |
| AMEX60DD001269 | TMEM150A |
| AMEX60DD032254 | AMEX60DD032254 |
| AMEX60DDU001009026 | AMEX60DDU001009026 |
| AMEX60DDU001005427 | AMEX60DDU001005427 |
| AMEX60DD003772 | MONAX_5E004990[nr] |
| AMEX60DDU001021237 | AMEX60DDU001021237 |
| AMEX60DD032044 | SLC44A2 |
| AMEX60DDU001003876 | AMEX60DDU001003876 |
| AMEX60DD014776 | AMEX60DD014776 |
| AMEX60DDU001015830 | AMEX60DDU001015830 |
| AMEX60DDU001018688 | AMEX60DDU001018688 |
| AMEX60DD002204 | LOC106482174[nr]\|KIF1A[hs] |
| AMEX60DD052018 | ROHU_007132[nr] |
| AMEX60DD030335 | UBQ[nr] |
| AMEX60DD008435 | AMEX60DD008435 |
| AMEX60DD024525 | AMEX60DD024525 |
| AMEX60DDU001008178 | AMEX60DDU001008178 |
| AMEX60DD038881 | DR999_PMT04410[nr]\|GNAL[hs] |
| AMEX60DDU001010897 | AMEX60DDU001010897 |
| AMEX60DD014361 | AMEX60DD014361 |
| AMEX60DD001977 | AMEX60DD001977 |
| AMEX60DDU001012984 | AMEX60DDU001012984 |
| AMEX60DD008106 | AMEX60DD008106 |
| AMEX60DDU001028510 | AMEX60DDU001028510 |
| AMEX60DDU001008463 | LOC107983103[nr] |
| AMEX60DDU001034697 | LOC108803220[nr] |
| AMEX60DDU001027588 | AMEX60DDU001027588 |
| AMEX60DDU001031231 | AMEX60DDU001031231 |
| AMEX60DDU001001424 | AMEX60DDU001001424 |
| AMEX60DD047736 | TMEM131 |
| AMEX60DDU001038664 | GSTENG00002864001[nr]\|CYFIP1[hs] |
| AMEX60DD019098 | AMEX60DD019098 |
| AMEX60DD011806 | VTI1B |
| AMEX60DDU001020157 | AMEX60DDU001020157 |
| AMEX60DDU001031275 | AMEX60DDU001031275 |
| AMEX60DD006963 | DR999_PMT15318[nr] |
| AMEX60DDU001031104 | AMEX60DDU001031104 |
| AMEX60DDU001018272 | PARPI_0007353[nr] |

| | |
|---|---|
| AMEX60DD022450 | SOSTDC1 |
| AMEX60DD056756 | AMEX60DD056756 |
| AMEX60DD055181 | LOC115093770[nr] |
| AMEX60DDU001006761 | AMEX60DDU001006761 |
| AMEX60DDU001026154 | AMEX60DDU001026154 |
| AMEX60DDU001038458 | AMEX60DDU001038458 |
| AMEX60DD049396 | FDX1.L[nr] |
| AMEX60DDU001023949 | AMEX60DDU001023949 |
| AMEX60DD029373 | HMGXB4 |
| AMEX60DDU001002916 | LOC109110470[nr] |
| AMEX60DD003316 | AMEX60DD003316 |
| AMEX60DD046172 | LOC114006288[nr] |
| AMEX60DDU001030824 | AMEX60DDU001030824 |
| AMEX60DD012775 | MPDU1 |
| AMEX60DDU001031800 | AMEX60DDU001031800 |
| AMEX60DD041688 | RNF165 |
| AMEX60DD003955 | AMEX60DD003955 |
| AMEX60DDU001013496 | AMEX60DDU001013496 |
| AMEX60DD032273 | LOC108803191[nr]\|ZNF84[hs] |
| AMEX60DD022103 | ST8SIA6 |
| AMEX60DD042825 | AMEX60DD042825 |
| AMEX60DDU001030288 | LOC112545447[nr] |
| AMEX60DD046408 | AMEX60DD046408 |
| AMEX60DD027790 | AMEX60DD027790 |
| AMEX60DD007660 | N323_07968[nr]\|CCDC59[hs] |
| AMEX60DD025619 | IRAK1.L[nr] |
| AMEX60DDU001027571 | AMEX60DDU001027571 |
| AMEX60DD020404 | TELO2 |
| AMEX60DD030128 | SYNPO |
| AMEX60DD016970 | ZNF821 |
| AMEX60DDU001030580 | AMEX60DDU001030580 |
| AMEX60DDU001038293 | SDCCAG8 |
| AMEX60DDU001024561 | AMEX60DDU001024561 |
| AMEX60DD033380 | FBXO25 |
| AMEX60DDU001024522 | AMEX60DDU001024522 |
| AMEX60DD011121 | ARMH4 |
| AMEX60DDU001026147 | AMEX60DDU001026147 |
| AMEX60DD014530 | H355_002137[nr] |
| AMEX60DD051375 | LOC115374818[nr] |
| AMEX60DDU001018352 | LOC106706345[nr]\|LOC105373926[hs] |
| AMEX60DDU001013766 | LOC107115508[nr]\|ZNF25[hs] |
| AMEX60DD002017 | AMEX60DD002017 |
| AMEX60DD052954 | SLF2 |
| AMEX60DDU001040218 | AMEX60DDU001040218 |
| AMEX60DDU001031311 | AMEX60DDU001031311 |

| | |
|---|---|
| AMEX60DD030011 | ACVR1B |
| AMEX60DDU001005525 | AMEX60DDU001005525 |
| AMEX60DD050496 | ZBTB34 |
| AMEX60DD049416 | POGLUT3 |
| AMEX60DDU001006948 | AMEX60DDU001006948 |
| AMEX60DD002937 | DPX16_20168[nr] |
| AMEX60DDU001039296 | AMEX60DDU001039296 |
| AMEX60DDU001009819 | AMEX60DDU001009819 |
| AMEX60DDU001019299 | AMEX60DDU001019299 |
| AMEX60DDU001000921 | SRSF6 |
| AMEX60DD035680 | SSTR4.L[nr]\|SSTR4[hs] |
| AMEX60DDU001038809 | AMEX60DDU001038809 |
| AMEX60DDU001004086 | AMEX60DDU001004086 |
| AMEX60DDU001017459 | AMEX60DDU001017459 |
| AMEX60DDU001033957 | D4764_09G0009520[nr] |
| AMEX60DD018977 | AMEX60DD018977 |
| AMEX60DD014722 | LOC114799672[nr] |
| AMEX60DDU001024915 | LOC114799672[nr]\|TARS1[hs] |
| AMEX60DD034898 | PACRG |
| AMEX60DD020219 | AMEX60DD020219 |
| AMEX60DD021606 | AMEX60DD021606 |
| AMEX60DD028972 | AMEX60DD028972 |
| AMEX60DD010768 | MDC1[nr] |
| AMEX60DDU001026622 | LOC106731944[nr] |
| AMEX60DDU001025595 | AMEX60DDU001025595 |
| AMEX60DDU001017089 | AMEX60DDU001017089 |
| AMEX60DD024012 | PPARG |
| AMEX60DD035363 | XPO1[hs] |
| AMEX60DDU001037869 | AMEX60DDU001037869 |
| AMEX60DDU001034286 | AMEX60DDU001034286 |
| AMEX60DD038344 | LOC108719126[nr]\|COL21A1[hs] |
| AMEX60DD004731 | CALCB |
| AMEX60DDU001016904 | ROHU_026682[nr] |
| AMEX60DDU001000198 | AMEX60DDU001000198 |
| AMEX60DDU001005500 | COLGALT1 |
| AMEX60DDU001015079 | AMEX60DDU001015079 |
| AMEX60DDU001034161 | AMEX60DDU001034161 |
| AMEX60DDU001019455 | LOC106703295[nr] |
| AMEX60DDU001028000 | AMEX60DDU001028000 |
| AMEX60DDU001039554 | AMEX60DDU001039554 |
| AMEX60DDU001026092 | AMEX60DDU001026092 |
| AMEX60DDU001013933 | LOC114595149[nr] |
| AMEX60DDU001009554 | AMEX60DDU001009554 |
| AMEX60DD039990 | MRPL53 |
| AMEX60DDU001030358 | AMEX60DDU001030358 |

| | |
|---|---|
| AMEX60DD022471 | AHR |
| AMEX60DDU001037899 | AMEX60DDU001037899 |
| AMEX60DD039895 | AMEX60DD039895 |
| AMEX60DDU001026136 | AMEX60DDU001026136 |
| AMEX60DD017976 | LOC115076129[nr]\|CMKLR1[hs] |
| AMEX60DD052773 | ZBED9[hs] |
| AMEX60DD050200 | LOC108427020[nr] |
| AMEX60DDU001004064 | AMEX60DDU001004064 |
| AMEX60DD014236 | TNFAIP8L1 |
| AMEX60DDU001008022 | AMEX60DDU001008022 |
| AMEX60DD023404 | AMEX60DD023404 |
| AMEX60DDU001011839 | AMEX60DDU001011839 |
| AMEX60DD029253 | AMEX60DD029253 |
| AMEX60DDU001036281 | AMEX60DDU001036281 |
| AMEX60DDU001041880 | EIF2B2[nr] |
| AMEX60DDU001026418 | LOC115014274[nr] |
| AMEX60DD048983 | AMEX60DD048983 |
| AMEX60DD003498 | AMEX60DD003498 |
| AMEX60DDU001038343 | AMEX60DDU001038343 |
| AMEX60DDU001023954 | AMEX60DDU001023954 |
| AMEX60DDU001001689 | AMEX60DDU001001689 |
| AMEX60DD026701 | AMEX60DD026701 |
| AMEX60DDU001039283 | AMEX60DDU001039283 |
| AMEX60DD014253 | AMEX60DD014253 |
| AMEX60DD025351 | AMEX60DD025351 |
| AMEX60DDU001006422 | AMEX60DDU001006422 |
| AMEX60DD012611 | AMEX60DD012611 |
| AMEX60DDU001021212 | AMEX60DDU001021212 |
| AMEX60DD053359 | LOC106534789[nr]\|CPXM2[hs] |
| AMEX60DDU001006097 | AMEX60DDU001006097 |
| AMEX60DD004616 | CPSF7 |
| AMEX60DD026286 | AMEX60DD026286 |
| AMEX60DD052135 | PRXL2A |
| AMEX60DD045472 | LOC115426258[nr]\|HARBI1[hs] |
| AMEX60DDU001027799 | AMEX60DDU001027799 |
| AMEX60DDU001010279 | LOC112545447[nr] |
| AMEX60DD000671 | AMEX60DD000671 |
| AMEX60DDU001002830 | AMEX60DDU001002830 |
| AMEX60DD010025 | HSD17B1 |
| AMEX60DDU001012122 | AMEX60DDU001012122 |
| AMEX60DD018096 | CEACAM20[nr] |
| AMEX60DD002195 | E1301_TTI003913[nr]\|LOC340211[hs] |
| AMEX60DDU001041357 | AMEX60DDU001041357 |
| AMEX60DDU001019273 | AMEX60DDU001019273 |
| AMEX60DD002299 | AMEX60DD002299 |

| | |
|---|---|
| AMEX60DDU001031559 | LOC115531637[nr] |
| AMEX60DDU001037031 | AMEX60DDU001037031 |
| AMEX60DD041097 | AMEX60DD041097 |
| AMEX60DDU001014335 | AMEX60DDU001014335 |
| AMEX60DD048527 | MSL3 |
| AMEX60DDU001026936 | LOC107575093[nr] |
| AMEX60DD014418 | ABHD17A[nr]\|ABHD17AP4[hs] |
| AMEX60DD050328 | AB205_0218260[nr]\|CRAT[hs] |
| AMEX60DD019852 | AMEX60DD019852 |
| AMEX60DD008792 | AMEX60DD008792 |
| AMEX60DD002131 | LOC104078572[nr] |
| AMEX60DDU001024691 | AMEX60DDU001024691 |
| AMEX60DD020215 | LOC114592202[nr]\|ZNF658[hs] |
| AMEX60DDU001038445 | AMEX60DDU001038445 |
| AMEX60DD054044 | LOC115460223[nr]\|F8A1[hs] |
| AMEX60DD013338 | LOC115077457[nr]\|VN2R1P[hs] |
| AMEX60DDU001004727 | AMEX60DDU001004727 |
| AMEX60DD056076 | ITGB5 |
| AMEX60DD046355 | LOC115458945[nr]\|BNIP3[hs] |
| AMEX60DDU001007048 | AMEX60DDU001007048 |
| AMEX60DDU001016004 | AMEX60DDU001016004 |
| AMEX60DDU001006970 | LOC115460730[nr]\|LOC340211[hs] |
| AMEX60DD049945 | AMEX60DD049945 |
| AMEX60DD028229 | LOC115078388[nr] |
| AMEX60DDU001008210 | DOT1L |
| AMEX60DD054712 | NXN |
| AMEX60DDU001021552 | AMEX60DDU001021552 |
| AMEX60DD028325 | N/A |
| AMEX60DDU001021760 | AMEX60DDU001021760 |
| AMEX60DD053211 | AMEX60DD053211 |
| AMEX60DD013570 | DR999_PMT10907[nr]\|ABCA1[hs] |
| AMEX60DDU001026097 | AMEX60DDU001026097 |
| AMEX60DD014488 | AMEX60DD014488 |
| AMEX60DD014689 | AMEX60DD014689 |
| AMEX60DD015029 | AMEX60DD015029 |
| AMEX60DDU001016867 | AMEX60DDU001016867 |
| AMEX60DDU001000058 | E1301_TTI005140[nr]\|LOC100130764[hs] |
| AMEX60DDU001030868 | LOC106732754[nr] |
| AMEX60DDU001012874 | LOC107125165[nr] |
| AMEX60DDU001037002 | AMEX60DDU001037002 |
| AMEX60DDU001018839 | LOC115635630[nr] |
| AMEX60DDU001008097 | ARMT1[nr] |
| AMEX60DD033828 | DR999_PMT04026[nr]\|ORC3[hs] |
| AMEX60DD032547 | IFT172 |
| AMEX60DDU001031273 | AMEX60DDU001031273 |

| | |
|---|---|
| AMEX60DD038068 | ELMO1 |
| AMEX60DDU001000974 | LOC115470720[nr] |
| AMEX60DDU001027545 | AMEX60DDU001027545 |
| AMEX60DDU001020998 | AMEX60DDU001020998 |
| AMEX60DDU001032943 | AMEX60DDU001032943 |
| AMEX60DD036013 | AMEX60DD036013 |
| AMEX60DDU001024420 | AMEX60DDU001024420 |
| AMEX60DDU001035279 | AMEX60DDU001035279 |
| AMEX60DDU001008290 | AMEX60DDU001008290 |
| AMEX60DD017927 | LOC112543511[nr] |
| AMEX60DDU001004194 | AMEX60DDU001004194 |
| AMEX60DD043744 | LOC102688441[nr]\|PTPN9[hs] |
| AMEX60DD015810 | LOC115080455[nr]\|ZNF398[hs] |
| AMEX60DDU001005935 | AMEX60DDU001005935 |
| AMEX60DDU001009645 | LOC102079249[nr] |
| AMEX60DDU001003383 | AMEX60DDU001003383 |
| AMEX60DD002922 | DR999_PMT17896[nr]\|BOLA3[hs] |
| AMEX60DD054118 | ACACA[nr] |
| AMEX60DDU001017833 | AMEX60DDU001017833 |
| AMEX60DDU001019548 | AMEX60DDU001019548 |
| AMEX60DDU001013304 | LOC112547415[nr] |
| AMEX60DD009756 | RPRML |
| AMEX60DD041214 | LOC107106186[nr]\|ZNF268[hs] |
| AMEX60DDU001013072 | AMEX60DDU001013072 |
| AMEX60DDU001041304 | AMEX60DDU001041304 |
| AMEX60DDU001020296 | LOC112547415[nr] |
| AMEX60DD042895 | AMEX60DD042895 |
| AMEX60DDU001018854 | AMEX60DDU001018854 |
| AMEX60DD025331 | TRMT112 |
| AMEX60DDU001025633 | AMEX60DDU001025633 |
| AMEX60DDU001023509 | AMEX60DDU001023509 |
| AMEX60DDU001022698 | LOC106487517[nr]\|DHX29[hs] |
| AMEX60DD035360 | EOD39_5801[nr] |
| AMEX60DDU001008781 | LOC112545447[nr] |
| AMEX60DDU001027340 | SLC66A2 |
| AMEX60DDU001009064 | AMEX60DDU001009064 |
| AMEX60DDU001008603 | AMEX60DDU001008603 |
| AMEX60DD023631 | AMEX60DD023631 |
| AMEX60DDU001011141 | AMEX60DDU001011141 |
| AMEX60DD036998 | AMEX60DD036998 |
| AMEX60DD007039 | CNOT4 |
| AMEX60DDU001017766 | AMEX60DDU001017766 |
| AMEX60DD053807 | ARHGEF12 |
| AMEX60DD009225 | GSTM1[hs] |
| AMEX60DDU001018488 | AMEX60DDU001018488 |

| | |
| --- | --- |
| AMEX60DD001500 | LOC103191471[nr]\|PHF13[hs] |
| AMEX60DDU001002287 | TUT7 |
| AMEX60DD030265 | AMEX60DD030265 |
| AMEX60DD032535 | ZNF512 |
| AMEX60DDU001004599 | LOC107104854[nr] |
| AMEX60DDU001008432 | LOC102461666[nr] |
| AMEX60DD055717 | AMEX60DD055717 |
| AMEX60DDU001036052 | XELAEV_18023496MG[nr] |
| AMEX60DDU001010621 | LOC112547415[nr] |
| AMEX60DD031761 | MAP2K7 |
| AMEX60DDU001012315 | AMEX60DDU001012315 |
| AMEX60DDU001039033 | AMEX60DDU001039033 |
| AMEX60DD002059 | AMEX60DD002059 |
| AMEX60DD014412 | AMEX60DD014412 |
| AMEX60DDU001025578 | UY3_00081[nr] |
| AMEX60DDU001022588 | AMEX60DDU001022588 |
| AMEX60DDU001042267 | LOC107378481[nr] |
| AMEX60DDU001035110 | AMEX60DDU001035110 |
| AMEX60DD047022 | AMEX60DD047022 |
| AMEX60DDU001041166 | AMEX60DDU001041166 |
| AMEX60DDU001008782 | AMEX60DDU001008782 |
| AMEX60DD036772 | LOC107122448[nr]\|ZSCAN31[hs] |
| AMEX60DD015000 | LOC113746826[nr] |
| AMEX60DDU001038013 | AMEX60DDU001038013 |
| AMEX60DDU001028772 | AMEX60DDU001028772 |
| AMEX60DDU001001068 | LOC112547415[nr] |
| AMEX60DDU001002289 | AMEX60DDU001002289 |
| AMEX60DD043920 | SPARCL1 |
| AMEX60DD048204 | CD99[nr] |
| AMEX60DDU001031632 | VMD2[nr] |
| AMEX60DDU001032355 | LOC106538964[nr] |
| AMEX60DD052282 | RPS6.L[nr] |
| AMEX60DDU001041675 | AMEX60DDU001041675 |
| AMEX60DDU001017834 | AMEX60DDU001017834 |
| AMEX60DD004989 | SLC17A6 |
| AMEX60DDU001026807 | AMEX60DDU001026807 |
| AMEX60DDU001038496 | AMEX60DDU001038496 |
| AMEX60DD034942 | LOC101945432[nr] |
| AMEX60DDU001040419 | D9C73_027967[nr] |
| AMEX60DDU001036689 | AMEX60DDU001036689 |
| AMEX60DD025402 | EML3 |
| AMEX60DD021178 | LOC102346608[nr] |
| AMEX60DDU001019691 | IP6K3[nr] |
| AMEX60DD017631 | AMEX60DD017631 |
| AMEX60DDU001039817 | AMEX60DDU001039817 |

| | |
| --- | --- |
| AMEX60DDU001006102 | AMEX60DDU001006102 |
| AMEX60DDU001031551 | AMEX60DDU001031551 |
| AMEX60DDU001000438 | AMEX60DDU001000438 |
| AMEX60DDU001005763 | AMEX60DDU001005763 |
| AMEX60DD041041 | LOC115481433[nr] |
| AMEX60DD029084 | MTIF3[nr] |
| AMEX60DD016277 | AKT1S1 |
| AMEX60DDU001013433 | AMEX60DDU001013433 |
| AMEX60DDU001035006 | AMEX60DDU001035006 |
| AMEX60DDU001001441 | AMEX60DDU001001441 |
| AMEX60DD033215 | KCTD21 |
| AMEX60DDU001019111 | IP6K3[nr] |
| AMEX60DDU001011030 | LOC115088534[nr]\|HARBI1[hs] |
| AMEX60DD015806 | LOC101944279[nr]\|ZNF777[hs] |
| AMEX60DD023071 | AMEX60DD023071 |
| AMEX60DD028843 | LOC115476613[nr]\|UQCRQ[hs] |
| AMEX60DD010813 | RPS18 |
| AMEX60DDU001004820 | AMEX60DDU001004820 |
| AMEX60DD056699 | LOC114789697[nr]\|ZNF420[hs] |
| AMEX60DD044628 | RPL31 |
| AMEX60DDU001004857 | LOC115465250[nr]\|COQ3[hs] |
| AMEX60DD044155 | KIAA1958 |
| AMEX60DDU001024363 | AMEX60DDU001024363 |
| AMEX60DD003620 | SLC30A4 |
| AMEX60DD055631 | AMEX60DD055631 |
| AMEX60DDU001003490 | AMEX60DDU001003490 |
| AMEX60DD021357 | LOC115084076[nr]\|SCN2A[hs] |
| AMEX60DD003792 | LOC115074782[nr]\|ZNF592[hs] |
| AMEX60DDU001008688 | AMEX60DDU001008688 |
| AMEX60DDU001029097 | AMEX60DDU001029097 |
| AMEX60DD020279 | AMEX60DD020279 |
| AMEX60DD005745 | PAFAH2 |
| AMEX60DD050855 | AV530_002112[nr] |
| AMEX60DD005901 | MRPS15 |
| AMEX60DD024603 | LOC115100677[nr]\|SERTAD2[hs] |
| AMEX60DDU001030045 | AMEX60DDU001030045 |
| AMEX60DD010464 | LOC115085847[nr]\|TRIM39-RPP21[hs] |
| AMEX60DD020654 | AMEX60DD020654 |
| AMEX60DDU001035246 | AMEX60DDU001035246 |
| AMEX60DD004711 | LOC104150463[nr] |
| AMEX60DDU001042204 | ROHU_016695[nr]\|HARBI1[hs] |
| AMEX60DDU001000487 | AMEX60DDU001000487 |
| AMEX60DDU001028927 | AMEX60DDU001028927 |
| AMEX60DD014321 | NMRK2 |
| AMEX60DDU001015770 | AMEX60DDU001015770 |

| | |
|---|---|
| AMEX60DD027145 | ANGPT4[hs] |
| AMEX60DD006602 | NDUFA9 |
| AMEX60DDU001027848 | AMEX60DDU001027848 |
| AMEX60DD039147 | FBXO15 |
| AMEX60DD020046 | HYI |
| AMEX60DDU001017689 | AMEX60DDU001017689 |
| AMEX60DDU001034932 | AMEX60DDU001034932 |
| AMEX60DD020770 | AMEX60DD020770 |
| AMEX60DDU001028929 | AMEX60DDU001028929 |
| AMEX60DD024241 | LOC115471609[nr]\|APEH[hs] |
| AMEX60DD043636 | LOC101951403[nr]\|ZNF544[hs] |
| AMEX60DDU001032499 | AMEX60DDU001032499 |
| AMEX60DDU001039533 | AMEX60DDU001039533 |
| AMEX60DDU001034678 | AMEX60DDU001034678 |
| AMEX60DDU001027776 | LOC107982642[nr] |
| AMEX60DD042650 | CHD1 |
| AMEX60DD042632 | LIX1.L[nr]\|LIX1[hs] |
| AMEX60DD046547 | AMEX60DD046547 |
| AMEX60DD024992 | DR999_PMT04687[nr]\|CTSF[hs] |
| AMEX60DD024558 | MIA |
| AMEX60DD000584 | AMEX60DD000584 |
| AMEX60DD050289 | GLE1 |
| AMEX60DDU001033557 | LOC108698892[nr]\|ERV3-2[hs] |
| AMEX60DD032226 | LOC108803380[nr]\|ZNF624[hs] |
| AMEX60DDU001032974 | AMEX60DDU001032974 |
| AMEX60DDU001002909 | LOC102461666[nr] |
| AMEX60DDU001006657 | AMEX60DDU001006657 |
| AMEX60DDU001017811 | AMEX60DDU001017811 |
| AMEX60DD000076 | AMEX60DD000076 |
| AMEX60DD032141 | AMEX60DD032141 |
| AMEX60DD014884 | ADAM15 |
| AMEX60DDU001006567 | AMEX60DDU001006567 |
| AMEX60DDU001028050 | AMEX60DDU001028050 |
| AMEX60DDU001042218 | AMEX60DDU001042218 |
| AMEX60DD036664 | LOC100670026[nr]\|PRDM9[hs] |
| AMEX60DDU001032212 | AMEX60DDU001032212 |
| AMEX60DDU001026792 | AMEX60DDU001026792 |
| AMEX60DD037188 | STAG2 |
| AMEX60DD022736 | SNRK |
| AMEX60DDU001024289 | AMEX60DDU001024289 |
| AMEX60DDU001014328 | SLTM[nr] |
| AMEX60DD048805 | EDNRB |
| AMEX60DD055556 | CWC22 |
| AMEX60DD006285 | PHYH[hs] |
| AMEX60DDU001022203 | AMEX60DDU001022203 |

| | |
|---|---|
| AMEX60DDU001019083 | AMEX60DDU001019083 |
| AMEX60DD021165 | GNA12 |
| AMEX60DDU001010144 | LOC108713579[nr] |
| AMEX60DD055627 | AMEX60DD055627 |
| AMEX60DDU001017690 | LOC108698892[nr]\|TMEM161B[hs] |
| AMEX60DDU001021578 | AMEX60DDU001021578 |
| AMEX60DDU001036668 | AMEX60DDU001036668 |
| AMEX60DD006928 | TMEM121B |
| AMEX60DDU001017904 | AMEX60DDU001017904 |
| AMEX60DD025280 | DNAJC4 |
| AMEX60DDU001032557 | AMEX60DDU001032557 |
| AMEX60DDU001031110 | AMEX60DDU001031110 |
| AMEX60DD039337 | AMEX60DD039337 |
| AMEX60DDU001018381 | AMEX60DDU001018381 |
| AMEX60DD055401 | SPAG16 |
| AMEX60DDU001015098 | LOC104942223[nr] |
| AMEX60DD040593 | AMEX60DD040593 |
| AMEX60DDU001029708 | AMEX60DDU001029708 |
| AMEX60DD001241 | SEMA4C |
| AMEX60DD023186 | SHQ1 |
| AMEX60DD011990 | MIS18BP1A[nr]\|MIS18BP1[hs] |
| AMEX60DD024452 | DMAC2 |
| AMEX60DDU001001751 | AMEX60DDU001001751 |
| AMEX60DD051227 | LOC112547415[nr] |
| AMEX60DD050931 | AMEX60DD050931 |
| AMEX60DDU001005313 | AMEX60DDU001005313 |
| AMEX60DD033694 | AMEX60DD033694 |
| AMEX60DD026837 | MLF2 |
| AMEX60DDU001023241 | AMEX60DDU001023241 |
| AMEX60DD041224 | AMEX60DD041224 |
| AMEX60DD034530 | AMEX60DD034530 |
| AMEX60DDU001003950 | AMEX60DDU001003950 |
| AMEX60DD022331 | COL28A1 |
| AMEX60DD018082 | MEGF8 |
| AMEX60DDU001011645 | AMEX60DDU001011645 |
| AMEX60DDU001031316 | AMEX60DDU001031316 |
| AMEX60DDU001039334 | AMEX60DDU001039334 |
| AMEX60DDU001021264 | AMEX60DDU001021264 |
| AMEX60DDU001014830 | AMEX60DDU001014830 |
| AMEX60DDU001003988 | LOC102444972[nr] |
| AMEX60DDU001040776 | AMEX60DDU001040776 |
| AMEX60DDU001019142 | LOC104396253[nr] |
| AMEX60DDU001037368 | LOC103278924[nr] |
| AMEX60DDU001026512 | AMEX60DDU001026512 |
| AMEX60DD021772 | AMEX60DD021772 |

| | |
|---|---|
| AMEX60DDU001008056 | AMEX60DDU001008056 |
| AMEX60DDU001008700 | AMEX60DDU001008700 |
| AMEX60DDU001008968 | AMEX60DDU001008968 |
| AMEX60DD030003 | IP6K3[nr] |
| AMEX60DDU001014734 | AMEX60DDU001014734 |
| AMEX60DDU001028276 | LOC112547415[nr] |
| AMEX60DD006655 | AMEX60DD006655 |
| AMEX60DDU001017369 | AMEX60DDU001017369 |
| AMEX60DDU001009552 | LOC108698892[nr]\|NYNRIN[hs] |
| AMEX60DDU001027965 | AMEX60DDU001027965 |
| AMEX60DDU001038808 | AMEX60DDU001038808 |
| AMEX60DD048849 | MZT1 |
| AMEX60DDU001000951 | ACCS |
| AMEX60DD012074 | NUMB |
| AMEX60DD038563 | AMEX60DD038563 |
| AMEX60DD011368 | AMEX60DD011368 |
| AMEX60DDU001018497 | AMEX60DDU001018497 |
| AMEX60DDU001025413 | AMEX60DDU001025413 |
| AMEX60DD056389 | AMEX60DD056389 |
| AMEX60DDU001012400 | DPX16_12726[nr] |
| AMEX60DDU001003061 | AMEX60DDU001003061 |
| AMEX60DD008343 | SLC38A4 |
| AMEX60DDU001012101 | LOC102461666[nr] |
| AMEX60DD009326 | C16H14ORF93[nr]\|C14ORF93[hs] |
| AMEX60DD027096 | AMEX60DD027096 |
| AMEX60DDU001005954 | LOC115815316[nr] |
| AMEX60DDU001037118 | LOC106578354[nr] |
| AMEX60DD016608 | ITFG1 |
| AMEX60DD030334 | AMEX60DD030334 |
| AMEX60DDU001032275 | LOC115388170[nr] |
| AMEX60DD048389 | KLHL15 |
| AMEX60DDU001020739 | AMEX60DDU001020739 |
| AMEX60DDU001026970 | AMEX60DDU001026970 |
| AMEX60DD015443 | JOSD2 |
| AMEX60DD056535 | LOC112117970[nr]\|ZNF79[hs] |
| AMEX60DD037056 | RLIM |
| AMEX60DDU001021802 | LOC114595149[nr] |
| AMEX60DD028841 | AMEX60DD028841 |
| AMEX60DD003460 | DUI87_14056[nr] |
| AMEX60DDU001028847 | AMEX60DDU001028847 |
| AMEX60DDU001039249 | AMEX60DDU001039249 |
| AMEX60DD052476 | CDK1.L[nr]\|CDK1[hs] |
| AMEX60DDU001034863 | VMD2[nr] |
| AMEX60DDU001034737 | AMEX60DDU001034737 |
| AMEX60DDU001020081 | CCDC57[nr] |

| | |
|---|---|
| AMEX60DDU001010514 | LOC108701822[nr] |
| AMEX60DD040812 | MAF1 |
| AMEX60DD013071 | AMEX60DD013071 |
| AMEX60DD014323 | DR999_PMT17670[nr]\|ZFR[hs] |
| AMEX60DD000459 | LOC102930801[nr]\|RSPH14[hs] |
| AMEX60DD010477 | LOC115466187[nr]\|AGPAT1[hs] |
| AMEX60DDU001021245 | LOC115572840[nr] |
| AMEX60DDU001006189 | LOC112547415[nr] |
| AMEX60DD014956 | AMEX60DD014956 |
| AMEX60DDU001024921 | CYP4B1.2.L[nr]\|CYP4B1[hs] |
| AMEX60DDU001006254 | AMEX60DDU001006254 |
| AMEX60DD031373 | AMEX60DD031373 |
| AMEX60DD022344 | TAC1 |
| AMEX60DD038204 | VAPA |
| AMEX60DDU001009647 | AMEX60DDU001009647 |
| AMEX60DD049119 | DHRS12 |
| AMEX60DD052896 | LOC104350823[nr]\|FBXW4[hs] |
| AMEX60DDU001038787 | AMEX60DDU001038787 |
| AMEX60DD035428 | LOC115080906[nr] |
| AMEX60DDU001028467 | PARPI_0029261[nr] |
| AMEX60DDU001040626 | AMEX60DDU001040626 |
| AMEX60DD003799 | VMD2[nr] |
| AMEX60DDU001033560 | AMEX60DDU001033560 |
| AMEX60DD031782 | GTDC1 |
| AMEX60DD037058 | D9C73_027833[nr]\|LOC105373926[hs] |
| AMEX60DDU001037981 | AMEX60DDU001037981 |
| AMEX60DD046780 | AMEX60DD046780 |
| AMEX60DD032957 | AMEX60DD032957 |
| AMEX60DDU001012842 | AMEX60DDU001012842 |
| AMEX60DD042979 | SEMA4D |
| AMEX60DDU001038724 | Y1Q_0017852[nr]\|TMEM161B[hs] |
| AMEX60DDU001001014 | DHX36.S[nr] |
| AMEX60DDU001033049 | IP6K3[nr] |
| AMEX60DDU001002578 | LOC115358064[nr] |
| AMEX60DDU001020409 | LOC112844208[nr] |
| AMEX60DD037259 | AMEX60DD037259 |
| AMEX60DD024409 | BICRA |
| AMEX60DDU001011841 | AMEX60DDU001011841 |
| AMEX60DDU001005367 | AMEX60DDU001005367 |
| AMEX60DDU001010904 | LOC106732794[nr] |
| AMEX60DD051829 | LOC112547415[nr] |
| AMEX60DDU001001072 | AMEX60DDU001001072 |
| AMEX60DD003844 | PCLAF.S[nr]\|PCLAF[hs] |
| AMEX60DD003307 | AMEX60DD003307 |
| AMEX60DD022118 | PTER |

| | |
|---|---|
| AMEX60DD051855 | SEC24C |
| AMEX60DDU001014916 | LOC102461666[nr] |
| AMEX60DDU001021345 | AMEX60DDU001021345 |
| AMEX60DDU001022152 | AMEX60DDU001022152 |
| AMEX60DDU001027816 | LOC114112644[nr] |
| AMEX60DD005078 | AMEX60DD005078 |
| AMEX60DDU001040123 | LOC107982937[nr]\|RTL1[hs] |
| AMEX60DDU001032835 | AMEX60DDU001032835 |
| AMEX60DDU001014639 | AMEX60DDU001014639 |
| AMEX60DDU001009890 | LOC104528177[nr]\|KIAA1671[hs] |
| AMEX60DDU001003302 | LOC107385082[nr] |
| AMEX60DD001391 | AMEX60DD001391 |
| AMEX60DDU001013726 | AMEX60DDU001013726 |
| AMEX60DDU001010235 | ROHU_016695[nr]\|HARBI1[hs] |
| AMEX60DDU001012525 | AB205_0020800[nr] |
| AMEX60DDU001021020 | AMEX60DDU001021020 |
| AMEX60DDU001030029 | AMEX60DDU001030029 |
| AMEX60DD020239 | AMEX60DD020239 |
| AMEX60DDU001014684 | LOC114020171[nr] |
| AMEX60DD014360 | LOC115480319[nr]\|HARBI1[hs] |
| AMEX60DD046082 | SPON2 |
| AMEX60DD033448 | CILK1 |
| AMEX60DD034756 | AMEX60DD034756 |
| AMEX60DD008121 | LOC101944505[nr] |
| AMEX60DD010810 | B3GALT4[nr] |
| AMEX60DDU001002785 | AMEX60DDU001002785 |
| AMEX60DDU001024987 | VMD2[nr] |
| AMEX60DD012420 | LOC115271527[nr]\|ZFP1[hs] |
| AMEX60DDU001037379 | AMEX60DDU001037379 |
| AMEX60DDU001015389 | AMEX60DDU001015389 |
| AMEX60DD002786 | AMEX60DD002786 |
| AMEX60DDU001041264 | AMEX60DDU001041264 |
| AMEX60DDU001014589 | AMEX60DDU001014589 |
| AMEX60DDU001015455 | AMEX60DDU001015455 |
| AMEX60DDU001023929 | AMEX60DDU001023929 |
| AMEX60DDU001008587 | AMEX60DDU001008587 |
| AMEX60DDU001015913 | LOC105357518[nr] |
| AMEX60DDU001000967 | AMEX60DDU001000967 |
| AMEX60DD052840 | LOC115459261[nr] |
| AMEX60DD046026 | CUNH4ORF48[nr]\|C4ORF48[hs] |
| AMEX60DD046385 | ZNF180[nr]\|ZNF84[hs] |
| AMEX60DDU001004122 | AMEX60DDU001004122 |
| AMEX60DDU001007502 | AMEX60DDU001007502 |
| AMEX60DDU001031831 | UY3_00081[nr] |
| AMEX60DDU001001212 | AMEX60DDU001001212 |

| | |
|---|---|
| AMEX60DD003306 | AMEX60DD003306 |
| AMEX60DDU001016790 | AMEX60DDU001016790 |
| AMEX60DDU001034287 | AMEX60DDU001034287 |
| AMEX60DDU001010403 | AMEX60DDU001010403 |
| AMEX60DD023402 | AMEX60DD023402 |
| AMEX60DDU001013337 | AMEX60DDU001013337 |
| AMEX60DDU001029504 | AMEX60DDU001029504 |
| AMEX60DDU001008660 | AMEX60DDU001008660 |
| AMEX60DD043156 | SMC5 |
| AMEX60DDU001030855 | AMEX60DDU001030855 |
| AMEX60DD041208 | ZNF182 |
| AMEX60DD008923 | DDX20[nr] |
| AMEX60DDU001026049 | LOC112543511[nr] |
| AMEX60DD035844 | APLF |
| AMEX60DD055357 | PTTG1IP |
| AMEX60DD025607 | LOC115095665[nr]\|BICD2[hs] |
| AMEX60DD036870 | AMEX60DD036870 |
| AMEX60DDU001035196 | LOC115381268[nr] |
| AMEX60DDU001034750 | AMEX60DDU001034750 |
| AMEX60DD024160 | RAD54L2 |
| AMEX60DDU001029421 | AMEX60DDU001029421 |
| AMEX60DDU001021015 | AMEX60DDU001021015 |
| AMEX60DD032452 | AMEX60DD032452 |
| AMEX60DDU001037187 | AMEX60DDU001037187 |
| AMEX60DD025870 | LMTK2 |
| AMEX60DDU001020333 | AMEX60DDU001020333 |
| AMEX60DD050839 | XPO5[nr] |
| AMEX60DDU001023419 | AMEX60DDU001023419 |
| AMEX60DD003258 | LOC113405662[nr]\|OPA1[hs] |
| AMEX60DDU001033777 | AMEX60DDU001033777 |
| AMEX60DDU001029437 | AMEX60DDU001029437 |
| AMEX60DD020185 | AMEX60DD020185 |
| AMEX60DD014441 | SCAMP4 |
| AMEX60DD003285 | RCCD1 |
| AMEX60DD034347 | AMEX60DD034347 |
| AMEX60DDU001035659 | AMEX60DDU001035659 |
| AMEX60DD028443 | RALGAPB |
| AMEX60DD049299 | RPL21 |
| AMEX60DD001482 | ABCC5 |
| AMEX60DDU001028185 | AMEX60DDU001028185 |
| AMEX60DDU001002558 | AMEX60DDU001002558 |
| AMEX60DD021998 | AMEX60DD021998 |
| AMEX60DD033915 | AMEX60DD033915 |
| AMEX60DD048722 | AMEX60DD048722 |
| AMEX60DDU001034640 | LOC112546943[nr] |

| | |
| --- | --- |
| AMEX60DD024901 | AMEX60DD024901 |
| AMEX60DD017215 | RGS9BP |
| AMEX60DDU001019645 | IP6K3[nr] |
| AMEX60DD043525 | AMEX60DD043525 |
| AMEX60DD037817 | DNAAF6 |
| AMEX60DD043599 | CIRP-BETA[nr]\|CIRBP[hs] |
| AMEX60DDU001028967 | LOC112547415[nr] |
| AMEX60DDU001036408 | LOC112543511[nr] |
| AMEX60DDU001018155 | AMEX60DDU001018155 |
| AMEX60DD042299 | MTX3 |
| AMEX60DDU001040802 | AMEX60DDU001040802 |
| AMEX60DDU001007317 | OLFM2 |
| AMEX60DDU001005685 | AMEX60DDU001005685 |
| AMEX60DD035773 | SLX4IP |
| AMEX60DD012563 | SPEN[nr] |
| AMEX60DD050595 | AMEX60DD050595 |
| AMEX60DD012133 | AMEX60DD012133 |
| AMEX60DD036913 | DR999_PMT01182[nr]\|P2RY4[hs] |
| AMEX60DD046736 | NPM[nr] |
| AMEX60DD046103 | POLR1A |
| AMEX60DDU001025320 | AMEX60DDU001025320 |
| AMEX60DD017650 | KCTD15 |
| AMEX60DDU001025471 | LOC109111278[nr] |
| AMEX60DDU001027581 | AMEX60DDU001027581 |
| AMEX60DD011137 | TMEM260 |
| AMEX60DD017049 | AMEX60DD017049 |
| AMEX60DD042517 | AMEX60DD042517 |
| AMEX60DDU001034419 | AMEX60DDU001034419 |
| AMEX60DD000667 | VPS29 |
| AMEX60DD046568 | LOC102367929[nr]\|ZNF268[hs] |
| AMEX60DD032197 | AMEX60DD032197 |
| AMEX60DDU001009079 | AMEX60DDU001009079 |
| AMEX60DDU001042099 | AMEX60DDU001042099 |
| AMEX60DDU001004518 | LOC115087006[nr] |
| AMEX60DDU001034978 | AMEX60DDU001034978 |
| AMEX60DDU001003384 | GGCX |
| AMEX60DDU001020639 | AMEX60DDU001020639 |
| AMEX60DDU001042143 | RNF213 |
| AMEX60DDU001008855 | AMEX60DDU001008855 |
| AMEX60DDU001005785 | AMEX60DDU001005785 |
| AMEX60DD009585 | AMEX60DD009585 |
| AMEX60DDU001034688 | EOD39_13089[nr] |
| AMEX60DD006894 | KDM5A[nr]\|SLC6A13[hs] |
| AMEX60DDU001036220 | AMEX60DDU001036220 |
| AMEX60DDU001030395 | LOC115470720[nr] |

| | |
| --- | --- |
| AMEX60DDU001041985 | AMEX60DDU001041985 |
| AMEX60DD007947 | LOC115479074[nr]\|GCC1[hs] |
| AMEX60DD027648 | YWHAB[nr] |
| AMEX60DDU001009438 | AMEX60DDU001009438 |
| AMEX60DD039861 | AMEX60DD039861 |
| AMEX60DDU001040173 | AMEX60DDU001040173 |
| AMEX60DDU001031462 | AMEX60DDU001031462 |
| AMEX60DDU001009471 | AMEX60DDU001009471 |
| AMEX60DDU001009699 | AMEX60DDU001009699 |
| AMEX60DD013347 | AMEX60DD013347 |
| AMEX60DDU001009786 | AMEX60DDU001009786 |
| AMEX60DDU001008365 | AMEX60DDU001008365 |
| AMEX60DDU001009989 | AMEX60DDU001009989 |
| AMEX60DD056561 | LOC102932778[nr]\|ZNF420[hs] |
| AMEX60DD035310 | LOC114019771[nr] |
| AMEX60DDU001022750 | AMEX60DDU001022750 |
| AMEX60DDU001028991 | AMEX60DDU001028991 |
| AMEX60DD022038 | CCK |
| AMEX60DD009204 | AMEX60DD009204 |
| AMEX60DD003469 | AMEX60DD003469 |
| AMEX60DDU001035876 | DNAH10[nr] |
| AMEX60DDU001026871 | GSTENG00038597001[nr]\|XAB2[hs] |
| AMEX60DDU001000484 | AMEX60DDU001000484 |
| AMEX60DD055519 | LOC100083243[nr]\|AHR[hs] |
| AMEX60DD014219 | AMEX60DD014219 |
| AMEX60DD048014 | SLC5A7 |
| AMEX60DDU001005475 | AMEX60DDU001005475 |
| AMEX60DDU001012909 | LOC115090287[nr] |
| AMEX60DD035339 | TFB2M[nr] |
| AMEX60DD001354 | LOC115092844[nr] |
| AMEX60DDU001033647 | AMEX60DDU001033647 |
| AMEX60DD039713 | TCEA1 |
| AMEX60DD048267 | ATP4B |
| AMEX60DDU001021137 | AMEX60DDU001021137 |
| AMEX60DDU001010299 | AMEX60DDU001010299 |
| AMEX60DD025276 | SAC3D1 |
| AMEX60DDU001015413 | AMEX60DDU001015413 |
| AMEX60DD031455 | AMEX60DD031455 |
| AMEX60DDU001025740 | AMEX60DDU001025740 |
| AMEX60DDU001039382 | AMEX60DDU001039382 |
| AMEX60DDU001026620 | LOC115384260[nr] |
| AMEX60DDU001034620 | AMEX60DDU001034620 |
| AMEX60DD042386 | AMEX60DD042386 |
| AMEX60DD047215 | AMEX60DD047215 |
| AMEX60DDU001003610 | LOC106702273[nr]\|ENV[hs] |

| | |
| --- | --- |
| AMEX60DDU001016562 | AMEX60DDU001016562 |
| AMEX60DD005940 | CUNH1ORF216[nr]\|C1ORF216[hs] |
| AMEX60DDU001026739 | AMEX60DDU001026739 |
| AMEX60DD005437 | AMEX60DD005437 |
| AMEX60DD005661 | AMEX60DD005661 |
| AMEX60DDU001011330 | LOC115470720[nr] |
| AMEX60DD005149 | ACTG1 |
| AMEX60DD035614 | SLC1A4 |
| AMEX60DD053852 | CCDC153 |
| AMEX60DD000839 | LOC110512753[nr]\|GRK3[hs] |
| AMEX60DDU001005013 | LOC115117209[nr] |
| AMEX60DDU001020627 | AMEX60DDU001020627 |
| AMEX60DDU001041244 | AMEX60DDU001041244 |
| AMEX60DDU001006406 | AMEX60DDU001006406 |
| AMEX60DDU001025644 | AMEX60DDU001025644 |
| AMEX60DD001321 | LOC115092442[nr]\|MCHR1[hs] |
| AMEX60DD037882 | AMEX60DD037882 |
| AMEX60DDU001021896 | AMEX60DDU001021896 |
| AMEX60DDU001002223 | XELAEV_18000510MG[nr] |
| AMEX60DDU001018865 | LOC105357518[nr] |
| AMEX60DD046704 | LOC101113241[nr] |
| AMEX60DD007742 | FRS2 |
| AMEX60DDU001000170 | LOC113406115[nr]\|LOC105373926[hs] |
| AMEX60DD005849 | EPHA10[nr]\|EPHA7[hs] |
| AMEX60DDU001039297 | AMEX60DDU001039297 |
| AMEX60DD015245 | DYNLRB2 |
| AMEX60DD036474 | YIPF3 |
| AMEX60DDU001039389 | AMEX60DDU001039389 |
| AMEX60DDU001004137 | AMEX60DDU001004137 |
| AMEX60DDU001018353 | LOC116039121[nr]\|LOC105377641[hs] |
| AMEX60DDU001024118 | AMEX60DDU001024118 |
| AMEX60DD045755 | LOC104563514[nr]\|SEPSECS[hs] |
| AMEX60DD003197 | AMEX60DD003197 |
| AMEX60DD001402 | NFU1 |
| AMEX60DD033600 | LOC102461666[nr] |
| AMEX60DDU001024901 | LOC115090287[nr] |
| AMEX60DD035531 | AMEX60DD035531 |
| AMEX60DD015433 | AMEX60DD015433 |
| AMEX60DDU001019612 | AMEX60DDU001019612 |
| AMEX60DDU001038188 | AMEX60DDU001038188 |
| AMEX60DD040085 | LRRC69 |
| AMEX60DDU001028372 | AMEX60DDU001028372 |
| AMEX60DD055942 | HNMT[nr] |
| AMEX60DD038233 | AMEX60DD038233 |
| AMEX60DDU001002124 | AKAP13 |

| | |
|---|---|
| AMEX60DDU001024745 | AMEX60DDU001024745 |
| AMEX60DDU001017498 | AMEX60DDU001017498 |
| AMEX60DDU001018419 | AMEX60DDU001018419 |
| AMEX60DDU001023623 | AMEX60DDU001023623 |
| AMEX60DDU001019283 | AMEX60DDU001019283 |
| AMEX60DDU001038058 | AMEX60DDU001038058 |
| AMEX60DD016969 | ATXN1L |
| AMEX60DD044865 | FGF-2[nr]\|FGF2[hs] |
| AMEX60DDU001023881 | AMEX60DDU001023881 |
| AMEX60DD007662 | AMEX60DD007662 |
| AMEX60DD029547 | AMEX60DD029547 |
| AMEX60DDU001020861 | UY3_01783[nr] |
| AMEX60DDU001018186 | AMEX60DDU001018186 |
| AMEX60DD045523 | LOC103278924[nr]\|NYNRIN[hs] |
| AMEX60DD050569 | LOC103278924[nr]\|NYNRIN[hs] |
| AMEX60DDU001036117 | ROHU_036853[nr] |
| AMEX60DDU001009496 | CDC123 |
| AMEX60DD043945 | DR999_PMT09025[nr]\|POLR1E[hs] |
| AMEX60DD015034 | CRTC2 |
| AMEX60DD023738 | TASOR |
| AMEX60DDU001019188 | AMEX60DDU001019188 |
| AMEX60DDU001020650 | AMEX60DDU001020650 |
| AMEX60DDU001008675 | AMEX60DDU001008675 |
| AMEX60DD047568 | F5 |
| AMEX60DD020937 | USP31 |
| AMEX60DDU001039337 | AMEX60DDU001039337 |
| AMEX60DDU001034324 | AMEX60DDU001034324 |
| AMEX60DD056570 | AMEX60DD056570 |
| AMEX60DD013025 | EFNB3 |
| AMEX60DD034346 | HBS1L |
| AMEX60DDU001026083 | LOC112543511[nr] |
| AMEX60DD034360 | RPS14.L[nr]\|RPS14[hs] |
| AMEX60DD012782 | LOC115078472[nr]\|PLSCR3[hs] |
| AMEX60DD033000 | ITSN2 |
| AMEX60DDU001027507 | LOC102461666[nr] |
| AMEX60DD029355 | GGA1 |
| AMEX60DD055274 | LOC101799563[nr]\|MOB4[hs] |
| AMEX60DD011444 | AMEX60DD011444 |
| AMEX60DD056045 | AMEX60DD056045 |
| AMEX60DDU001016023 | AMEX60DDU001016023 |
| AMEX60DD003387 | IQGAP1 |
| AMEX60DDU001029331 | AMEX60DDU001029331 |
| AMEX60DDU001009756 | AMEX60DDU001009756 |
| AMEX60DD051470 | AMEX60DD051470 |
| AMEX60DDU001004254 | LOC115472739[nr] |

| | |
|---|---|
| AMEX60DD003532 | LRRK1 |
| AMEX60DDU001033651 | AMEX60DDU001033651 |
| AMEX60DDU001021373 | LOC112543511[nr] |
| AMEX60DDU001024698 | AMEX60DDU001024698 |
| AMEX60DDU001023831 | LOC115015101[nr] |
| AMEX60DDU001018532 | AMEX60DDU001018532 |
| AMEX60DDU001005188 | LOC112844208[nr] |
| AMEX60DD025225 | MUS81 |
| AMEX60DDU001021615 | AMEX60DDU001021615 |
| AMEX60DDU001007166 | AMEX60DDU001007166 |
| AMEX60DD043461 | TTC39B |
| AMEX60DDU001012893 | AMEX60DDU001012893 |
| AMEX60DD007478 | AMEX60DD007478 |
| AMEX60DDU001032871 | AMEX60DDU001032871 |
| AMEX60DDU001029566 | LYPA_23C008059[nr]\|LOC340211[hs] |
| AMEX60DD013662 | RNF126 |
| AMEX60DDU001034121 | AMEX60DDU001034121 |
| AMEX60DD038683 | AMEX60DD038683 |
| AMEX60DD017648 | CHST8 |
| AMEX60DD025734 | RNF216 |
| AMEX60DD001196 | AMEX60DD001196 |
| AMEX60DDU001022373 | AMEX60DDU001022373 |
| AMEX60DD010551 | LOC115468181[nr]\|TRIM39[hs] |
| AMEX60DD043947 | AMEX60DD043947 |
| AMEX60DDU001005524 | AMEX60DDU001005524 |
| AMEX60DD016060 | AMEX60DD016060 |
| AMEX60DDU001037105 | KIRREL3 |
| AMEX60DDU001019464 | ROHU_010610[nr] |
| AMEX60DDU001006499 | LOC105357518[nr] |
| AMEX60DDU001017028 | LOC111606787[nr]\|ENV[hs] |
| AMEX60DD025223 | LOC115479628[nr]\|C11ORF95[hs] |
| AMEX60DD045659 | AMEX60DD045659 |
| AMEX60DD013226 | LOC112121230[nr] |
| AMEX60DD048570 | LOC116230771[nr]\|NLGN4X[hs] |
| AMEX60DD031521 | AMEX60DD031521 |
| AMEX60DDU001035762 | D4764_09G0006850[nr] |
| AMEX60DDU001035144 | AMEX60DDU001035144 |
| AMEX60DD022898 | AMEX60DD022898 |
| AMEX60DD037264 | FAM199X |
| AMEX60DD010994 | WDR89 |
| AMEX60DD023261 | AMEX60DD023261 |
| AMEX60DDU001020978 | AMEX60DDU001020978 |
| AMEX60DDU001010288 | AMEX60DDU001010288 |
| AMEX60DD004682 | LOC115472519[nr] |
| AMEX60DDU001031804 | AMEX60DDU001031804 |

| | |
| --- | --- |
| AMEX60DD010316 | AMEX60DD010316 |
| AMEX60DDU001005508 | AMEX60DDU001005508 |
| AMEX60DD050848 | DUI87_30211[nr]\|CACNA1B[hs] |
| AMEX60DD038476 | LOC110506554[nr]\|CDKAL1[hs] |
| AMEX60DD047427 | AMEX60DD047427 |
| AMEX60DDU001037633 | AMEX60DDU001037633 |
| AMEX60DD042867 | PPIC |
| AMEX60DD028576 | LOC107374453[nr] |
| AMEX60DDU001015453 | AMEX60DDU001015453 |
| AMEX60DD053407 | AMEX60DD053407 |
| AMEX60DD017017 | LOC112118529[nr]\|TERF2[hs] |
| AMEX60DDU001036414 | AMEX60DDU001036414 |
| AMEX60DD053868 | TRAPPC4 |
| AMEX60DDU001029017 | LOC115572840[nr] |
| AMEX60DD031551 | LOC115094265[nr] |
| AMEX60DDU001038330 | SEC61G |
| AMEX60DD012371 | EGK_17034[nr]\|ZNF300[hs] |
| AMEX60DD003671 | RSL24D1.S[nr]\|RSL24D1[hs] |
| AMEX60DDU001005972 | AMEX60DDU001005972 |
| AMEX60DD019946 | AMEX60DD019946 |
| AMEX60DDU001027918 | AMEX60DDU001027918 |
| AMEX60DD012360 | LOC115361035[nr] |
| AMEX60DDU001038667 | AMEX60DDU001038667 |
| AMEX60DD038841 | DR999_PMT07867[nr]\|HIVEP1[hs] |
| AMEX60DDU001015569 | AMEX60DDU001015569 |
| AMEX60DDU001000900 | AMEX60DDU001000900 |
| AMEX60DDU001039127 | LOC108697507[nr] |
| AMEX60DD044457 | LOC110083189[nr] |
| AMEX60DD010164 | UBE2Z |
| AMEX60DDU001018096 | AMEX60DDU001018096 |
| AMEX60DDU001006033 | ROHU_026682[nr] |
| AMEX60DD042797 | TICAM2 |
| AMEX60DDU001025914 | AMEX60DDU001025914 |
| AMEX60DDU001040703 | AMEX60DDU001040703 |
| AMEX60DD003297 | AMEX60DD003297 |
| AMEX60DD034235 | AMEX60DD034235 |
| AMEX60DD035483 | RALGAPA2 |
| AMEX60DDU001001483 | AMEX60DDU001001483 |
| AMEX60DD047326 | EVA1C |
| AMEX60DDU001029167 | AMEX60DDU001029167 |
| AMEX60DDU001000532 | LOC101942723[nr] |
| AMEX60DDU001009540 | AMEX60DDU001009540 |
| AMEX60DD003386 | AMEX60DD003386 |
| AMEX60DDU001016716 | AMEX60DDU001016716 |
| AMEX60DDU001011908 | AMEX60DDU001011908 |

| | |
| --- | --- |
| AMEX60DD030476 | CENPM[nr] |
| AMEX60DDU001020468 | AMEX60DDU001020468 |
| AMEX60DD025252 | RASGRP2[nr] |
| AMEX60DD001619 | LOC116035472[nr] |
| AMEX60DDU001003372 | AMEX60DDU001003372 |
| AMEX60DD050613 | RAB14[nr] |
| AMEX60DD030493 | AMEX60DD030493 |
| AMEX60DDU001016580 | AMEX60DDU001016580 |
| AMEX60DDU001007504 | LOC112547415[nr] |
| AMEX60DD029611 | CTDSP2 |
| AMEX60DD041899 | CAPSL.L[nr]\|CAPSL[hs] |
| AMEX60DD052658 | BLNK |
| AMEX60DDU001017785 | AMEX60DDU001017785 |
| AMEX60DDU001011592 | AMEX60DDU001011592 |
| AMEX60DDU001022113 | AMEX60DDU001022113 |
| AMEX60DDU001013395 | AMEX60DDU001013395 |
| AMEX60DDU001009564 | AMEX60DDU001009564 |
| AMEX60DDU001010142 | XELAEV_18005457MG[nr] |
| AMEX60DD018340 | ATP6V1G3 |
| AMEX60DDU001012945 | AMEX60DDU001012945 |
| AMEX60DD007855 | AMEX60DD007855 |
| AMEX60DDU001023663 | AMEX60DDU001023663 |
| AMEX60DDU001027361 | LOC102461666[nr] |
| AMEX60DDU001003167 | AMEX60DDU001003167 |
| AMEX60DD030500 | EP300 |
| AMEX60DDU001026345 | UY3_00081[nr] |
| AMEX60DD045348 | DCTD |
| AMEX60DD012534 | PARPI_0022122[nr] |
| AMEX60DD015576 | PARPI_0022122[nr] |
| AMEX60DD016582 | PARPI_0022122[nr] |
| AMEX60DD016995 | PARPI_0022122[nr] |
| AMEX60DD019044 | PARPI_0022122[nr] |
| AMEX60DD042132 | WEE2-AS1[hs] |
| AMEX60DD022426 | N307_01407[nr] |
| AMEX60DDU001025888 | AMEX60DDU001025888 |
| AMEX60DDU001000592 | AMEX60DDU001000592 |
| AMEX60DD050684 | LOC112432775[nr] |
| AMEX60DD028935 | AMEX60DD028935 |
| AMEX60DDU001021082 | AMEX60DDU001021082 |
| AMEX60DDU001035540 | AMEX60DDU001035540 |
| AMEX60DDU001011278 | AMEX60DDU001011278 |
| AMEX60DDU001005037 | AMEX60DDU001005037 |
| AMEX60DDU001021074 | AMEX60DDU001021074 |
| AMEX60DDU001001525 | AMEX60DDU001001525 |
| AMEX60DD029734 | LRP1 |

| | |
|---|---|
| AMEX60DD020414 | LOC103775382[nr]\|MAPK8IP3[hs] |
| AMEX60DDU001037201 | AMEX60DDU001037201 |
| AMEX60DD015555 | PDPR |
| AMEX60DDU001025984 | AMEX60DDU001025984 |
| AMEX60DD052776 | DNMBP |
| AMEX60DDU001041250 | AMEX60DDU001041250 |
| AMEX60DD046473 | LOC102183791[nr]\|PRDM9[hs] |
| AMEX60DDU001003350 | AMEX60DDU001003350 |
| AMEX60DDU001013269 | LOC106732794[nr] |
| AMEX60DDU001028117 | CB1_085717002[nr]\|HCG_1642748[hs] |
| AMEX60DD037441 | CD40LG |
| AMEX60DD034105 | AMEX60DD034105 |
| AMEX60DDU001034382 | AMEX60DDU001034382 |
| AMEX60DD003075 | LOC116223618[nr] |
| AMEX60DDU001003214 | AMEX60DDU001003214 |
| AMEX60DD019191 | AMEX60DD019191 |
| AMEX60DDU001027791 | AMEX60DDU001027791 |
| AMEX60DD053583 | AMEX60DD053583 |
| AMEX60DD015434 | SLC7A6 |
| AMEX60DDU001024206 | AMEX60DDU001024206 |
| AMEX60DD050446 | AMEX60DD050446 |
| AMEX60DD056497 | LOC114595135[nr]\|ZNF850[hs] |
| AMEX60DD007047 | AMEX60DD007047 |
| AMEX60DD025544 | HAUS7[nr] |
| AMEX60DDU001023992 | AMEX60DDU001023992 |
| AMEX60DD055666 | SLC25A12 |
| AMEX60DDU001025202 | LOC115356824[nr]\|DKFZP434O1635[hs] |
| AMEX60DD055583 | FKBP7 |
| AMEX60DDU001016040 | IP6K3[nr] |
| AMEX60DDU001017125 | ROHU_019343[nr] |
| AMEX60DDU001015266 | FAM193A[hs] |
| AMEX60DD042360 | AMEX60DD042360 |
| AMEX60DDU001004664 | AMEX60DDU001004664 |
| AMEX60DDU001027127 | AMEX60DDU001027127 |
| AMEX60DDU001006784 | AMEX60DDU001006784 |
| AMEX60DDU001020532 | AMEX60DDU001020532 |
| AMEX60DDU001014334 | AMEX60DDU001014334 |
| AMEX60DDU001011326 | AMEX60DDU001011326 |
| AMEX60DDU001032595 | SLTM[nr] |
| AMEX60DD001400 | ANXA4 |
| AMEX60DDU001036124 | CIB84_003366[nr]\|USP32[hs] |
| AMEX60DDU001016230 | PAF1 |
| AMEX60DDU001041167 | AMEX60DDU001041167 |
| AMEX60DD021071 | ABT1 |
| AMEX60DDU001029311 | AMEX60DDU001029311 |

| | |
| --- | --- |
| AMEX60DD028044 | SRRM2 |
| AMEX60DDU001036693 | AMEX60DDU001036693 |
| AMEX60DDU001023217 | AMEX60DDU001023217 |
| AMEX60DDU001023235 | AMEX60DDU001023235 |
| AMEX60DDU001003582 | NDUFA1[hs] |
| AMEX60DDU001022040 | AMEX60DDU001022040 |
| AMEX60DD002351 | AMEX60DD002351 |
| AMEX60DD018457 | AMEX60DD018457 |
| AMEX60DDU001004280 | AMEX60DDU001004280 |
| AMEX60DDU001002658 | LOC106514468[nr] |
| AMEX60DDU001003828 | AMEX60DDU001003828 |
| AMEX60DDU001005119 | AMEX60DDU001005119 |
| AMEX60DD049234 | LOC115092117[nr]\|N4BP2L2[hs] |
| AMEX60DDU001019534 | LOC102461666[nr] |
| AMEX60DDU001039823 | AMEX60DDU001039823 |
| AMEX60DDU001021475 | LOC112547415[nr] |
| AMEX60DDU001028530 | ROHU_001488[nr] |
| AMEX60DD017274 | RPS9 |
| AMEX60DDU001010018 | AMEX60DDU001010018 |
| AMEX60DDU001012282 | LOC101942723[nr] |
| AMEX60DD053802 | AMEX60DD053802 |
| AMEX60DDU001037535 | AMEX60DDU001037535 |
| AMEX60DD042558 | CETN3 |
| AMEX60DD035496 | NAA20 |
| AMEX60DD048365 | SENP7 |
| AMEX60DD008856 | HIPK1 |
| AMEX60DD016077 | LOC115081982[nr] |
| AMEX60DDU001019225 | AMEX60DDU001019225 |
| AMEX60DDU001010258 | CUL4B |
| AMEX60DDU001039203 | AMEX60DDU001039203 |
| AMEX60DD054765 | CENPV.L[nr]\|CENPV[hs] |
| AMEX60DDU001029525 | AMEX60DDU001029525 |
| AMEX60DDU001031109 | AMEX60DDU001031109 |
| AMEX60DD034403 | DPX16_9931[nr] |
| AMEX60DD035274 | DPX16_9931[nr] |
| AMEX60DD042706 | DPX16_9931[nr] |
| AMEX60DDU001002804 | CCDC57[nr] |
| AMEX60DDU001029806 | AMEX60DDU001029806 |
| AMEX60DDU001030467 | AMEX60DDU001030467 |
| AMEX60DDU001015092 | AMEX60DDU001015092 |
| AMEX60DD056287 | OJAV_G00209380[nr]\|BCS1L[hs] |
| AMEX60DD040989 | LOC103609617[nr]\|PRDM9[hs] |
| AMEX60DD052390 | AMEX60DD052390 |
| AMEX60DD000889 | AMEX60DD000889 |
| AMEX60DD050355 | GPR107 |

| | |
|---|---|
| AMEX60DDU001023497 | AMEX60DDU001023497 |
| AMEX60DDU001017279 | AMEX60DDU001017279 |
| AMEX60DDU001008441 | AMEX60DDU001008441 |
| AMEX60DDU001015514 | AMEX60DDU001015514 |
| AMEX60DDU001001015 | AMEX60DDU001001015 |
| AMEX60DD035069 | GTF3C1 |
| AMEX60DDU001004874 | AMEX60DDU001004874 |
| AMEX60DD010648 | AMEX60DD010648 |
| AMEX60DDU001008716 | AMEX60DDU001008716 |
| AMEX60DD023197 | PDZRN3 |
| AMEX60DDU001005032 | AMEX60DDU001005032 |
| AMEX60DD030903 | GGA3 |
| AMEX60DD020688 | AMEX60DD020688 |
| AMEX60DDU001016167 | LOC102461666[nr] |
| AMEX60DDU001003369 | AMEX60DDU001003369 |
| AMEX60DDU001039271 | PARPI_0017429[nr] |
| AMEX60DDU001001125 | AMEX60DDU001001125 |
| AMEX60DD032623 | DTNB |
| AMEX60DD034109 | AMEX60DD034109 |
| AMEX60DD050321 | AMEX60DD050321 |
| AMEX60DDU001027722 | AMEX60DDU001027722 |
| AMEX60DDU001039298 | LOC112843578[nr] |
| AMEX60DDU001019725 | AMEX60DDU001019725 |
| AMEX60DDU001004286 | AMEX60DDU001004286 |
| AMEX60DD051963 | BMPR1A |
| AMEX60DDU001015021 | PARPI_0000816[nr] |
| AMEX60DD033841 | TSTD3 |
| AMEX60DDU001029971 | EMB |
| AMEX60DDU001038307 | AMEX60DDU001038307 |
| AMEX60DDU001017639 | AMEX60DDU001017639 |
| AMEX60DDU001030859 | AMEX60DDU001030859 |
| AMEX60DDU001013763 | AMEX60DDU001013763 |
| AMEX60DD036610 | PRDM9[nr]\|LOC90346[hs] |
| AMEX60DD015540 | AMEX60DD015540 |
| AMEX60DD019610 | AMEX60DD019610 |
| AMEX60DDU001036252 | AMEX60DDU001036252 |
| AMEX60DD040022 | LRRCC1 |
| AMEX60DD044944 | AMEX60DD044944 |
| AMEX60DDU001014868 | AMEX60DDU001014868 |
| AMEX60DDU001008555 | LOC109085450[nr]\|LOC105373926[hs] |
| AMEX60DD001541 | AMEX60DD001541 |
| AMEX60DDU001020527 | D9C73_027967[nr] |
| AMEX60DD009233 | AMEX60DD009233 |
| AMEX60DD013108 | CNTROB |
| AMEX60DDU001023104 | AMEX60DDU001023104 |

| | |
| --- | --- |
| AMEX60DD004014 | TLN2 |
| AMEX60DDU001008053 | AMEX60DDU001008053 |
| AMEX60DDU001023930 | AMEX60DDU001023930 |
| AMEX60DDU001005089 | AMEX60DDU001005089 |
| AMEX60DD000723 | AMEX60DD000723 |
| AMEX60DDU001013129 | AMEX60DDU001013129 |
| AMEX60DDU001034492 | AMEX60DDU001034492 |
| AMEX60DD031486 | AMEX60DD031486 |
| AMEX60DD044023 | AMEX60DD044023 |
| AMEX60DDU001034868 | AMEX60DDU001034868 |
| AMEX60DDU001000019 | AMEX60DDU001000019 |
| AMEX60DD040307 | AMEX60DD040307 |
| AMEX60DD025350 | AMEX60DD025350 |
| AMEX60DD032901 | LOC108264069[nr] |
| AMEX60DD040835 | LOC101939809[nr]\|TBC1D20[hs] |
| AMEX60DD039876 | PRDM14 |
| AMEX60DD054285 | SUPT4H1[nr] |
| AMEX60DD040299 | AMEX60DD040299 |
| AMEX60DDU001013286 | AMEX60DDU001013286 |
| AMEX60DD046873 | IGSF3 |
| AMEX60DD023671 | BOD1 |
| AMEX60DDU001038254 | AMEX60DDU001038254 |
| AMEX60DD039243 | AMEX60DD039243 |
| AMEX60DD034289 | FNDC1 |
| AMEX60DDU001008233 | LOC108719068[nr] |
| AMEX60DD027134 | ROHU_012255[nr]\|TMEM74B[hs] |
| AMEX60DDU001006545 | AMEX60DDU001006545 |
| AMEX60DD042105 | GPX8 |
| AMEX60DD022508 | AMEX60DD022508 |
| AMEX60DD005850 | AMEX60DD005850 |
| AMEX60DD017616 | RHPN2 |
| AMEX60DD023140 | NISCH |
| AMEX60DD020668 | AMEX60DD020668 |
| AMEX60DD050902 | ABCA2 |
| AMEX60DD036769 | AMEX60DD036769 |
| AMEX60DDU001009091 | PARPI_0008250[nr] |
| AMEX60DDU001034776 | AMEX60DDU001034776 |
| AMEX60DD037851 | AMEX60DD037851 |
| AMEX60DDU001008305 | LOC115821221[nr] |
| AMEX60DD016474 | AMEX60DD016474 |
| AMEX60DD027908 | BRD8 |
| AMEX60DDU001011619 | AMEX60DDU001011619 |
| AMEX60DDU001017439 | AMEX60DDU001017439 |
| AMEX60DD030452 | AMEX60DD030452 |
| AMEX60DDU001037229 | AMEX60DDU001037229 |

| | |
|---|---|
| AMEX60DDU001018896 | AMEX60DDU001018896 |
| AMEX60DDU001037446 | AMEX60DDU001037446 |
| AMEX60DDU001017390 | E1301_TTI005140[nr] |
| AMEX60DDU001003105 | AMEX60DDU001003105 |
| AMEX60DDU001022934 | AMEX60DDU001022934 |
| AMEX60DD017906 | LOC115475930[nr] |
| AMEX60DD024689 | AMEX60DD024689 |
| AMEX60DD025376 | AMEX60DD025376 |
| AMEX60DDU001017754 | AMEX60DDU001017754 |
| AMEX60DDU001015398 | AMEX60DDU001015398 |
| AMEX60DDU001041103 | AMEX60DDU001041103 |
| AMEX60DDU001001929 | LOC107385082[nr] |
| AMEX60DD012088 | LOC101438757[nr]\|DPF3[hs] |
| AMEX60DD020493 | C1H1ORF35[nr]\|C1ORF35[hs] |
| AMEX60DDU001002313 | TUT7.L[nr] |
| AMEX60DDU001002338 | AMEX60DDU001002338 |
| AMEX60DDU001016193 | AMEX60DDU001016193 |
| AMEX60DD021202 | SNX8 |
| AMEX60DDU001003149 | AMEX60DDU001003149 |
| AMEX60DD014537 | RFX2 |
| AMEX60DDU001029426 | AMEX60DDU001029426 |
| AMEX60DDU001013985 | AMEX60DDU001013985 |
| AMEX60DDU001031149 | AMEX60DDU001031149 |
| AMEX60DD012580 | SPEN[nr] |
| AMEX60DD005107 | AMEX60DD005107 |
| AMEX60DDU001000692 | AMEX60DDU001000692 |
| AMEX60DD005295 | LOC112546540[nr] |
| AMEX60DDU001014391 | AMEX60DDU001014391 |
| AMEX60DDU001032114 | AMEX60DDU001032114 |
| AMEX60DDU001026269 | AMEX60DDU001026269 |
| AMEX60DDU001003900 | LOC102461666[nr] |
| AMEX60DD040173 | RIDA |
| AMEX60DDU001040258 | AMEX60DDU001040258 |
| AMEX60DD051088 | MIIP |
| AMEX60DDU001024000 | AMEX60DDU001024000 |
| AMEX60DDU001026121 | AMEX60DDU001026121 |
| AMEX60DD051302 | MMP23B |
| AMEX60DDU001017514 | AMEX60DDU001017514 |
| AMEX60DD027194 | LOC115635150[nr]\|IRF4[hs] |
| AMEX60DDU001006310 | AMEX60DDU001006310 |
| AMEX60DDU001037023 | AMEX60DDU001037023 |
| AMEX60DDU001029354 | AMEX60DDU001029354 |
| AMEX60DDU001018429 | LOC106733006[nr] |
| AMEX60DDU001013050 | AMEX60DDU001013050 |
| AMEX60DD015846 | CETP |

| | |
| --- | --- |
| AMEX60DD026961 | COL9A3.L[nr]\|COL9A3[hs] |
| AMEX60DDU001032600 | AMEX60DDU001032600 |
| AMEX60DD043542 | COQ2 |
| AMEX60DD031483 | ANAPC11 |
| AMEX60DD026085 | LOC115465743[nr]\|ZNF189[hs] |
| AMEX60DDU001001625 | AMEX60DDU001001625 |
| AMEX60DDU001002020 | LOC107688180[nr] |
| AMEX60DDU001040758 | AMEX60DDU001040758 |
| AMEX60DDU001000240 | AMEX60DDU001000240 |
| AMEX60DDU001011826 | AMEX60DDU001011826 |
| AMEX60DD000780 | UBE3B |
| AMEX60DD009051 | AMEX60DD009051 |
| AMEX60DDU001011288 | AMEX60DDU001011288 |
| AMEX60DD002658 | COPS9 |
| AMEX60DDU001034052 | AMEX60DDU001034052 |
| AMEX60DDU001007660 | AMEX60DDU001007660 |
| AMEX60DD035037 | NANP[nr] |
| AMEX60DDU001006832 | AMEX60DDU001006832 |
| AMEX60DDU001038348 | AMEX60DDU001038348 |
| AMEX60DD013772 | AMEX60DD013772 |
| AMEX60DDU001018273 | AMEX60DDU001018273 |
| AMEX60DD028378 | LOC114227192[nr] |
| AMEX60DD040181 | STK3 |
| AMEX60DDU001016764 | AMEX60DDU001016764 |
| AMEX60DDU001024196 | AMEX60DDU001024196 |
| AMEX60DD047246 | LOC112104639[nr]\|CLIC6[hs] |
| AMEX60DD055843 | GALNT13 |
| AMEX60DDU001002754 | AMEX60DDU001002754 |
| AMEX60DDU001000383 | AMEX60DDU001000383 |
| AMEX60DDU001020205 | AMEX60DDU001020205 |
| AMEX60DD008739 | MLN |
| AMEX60DDU001035845 | AMEX60DDU001035845 |
| AMEX60DD051136 | ANGPTL7 |
| AMEX60DDU001035449 | AMEX60DDU001035449 |
| AMEX60DDU001032118 | UY3_00202[nr] |
| AMEX60DD043600 | LOC115080640[nr]\|ZNF417[hs] |
| AMEX60DD005603 | AMEX60DD005603 |
| AMEX60DDU001004886 | AMEX60DDU001004886 |
| AMEX60DD042698 | AMEX60DD042698 |
| AMEX60DD048239 | EIF1AX |
| AMEX60DDU001025745 | AMEX60DDU001025745 |
| AMEX60DDU001023742 | AMEX60DDU001023742 |
| AMEX60DDU001025758 | AMEX60DDU001025758 |
| AMEX60DDU001003793 | AMEX60DDU001003793 |
| AMEX60DD052038 | LOC107108343[nr]\|CAPNS1[hs] |

| | |
|---|---|
| AMEX60DDU001020469 | AMEX60DDU001020469 |
| AMEX60DDU001030451 | AMEX60DDU001030451 |
| AMEX60DD006063 | CCDC28B |
| AMEX60DD041461 | LOC115077699[nr]\|VN2R1P[hs] |
| AMEX60DDU001031519 | LOC115371064[nr] |
| AMEX60DDU001025590 | AMEX60DDU001025590 |
| AMEX60DDU001032303 | AMEX60DDU001032303 |
| AMEX60DD034096 | AMEX60DD034096 |
| AMEX60DDU001025599 | AMEX60DDU001025599 |
| AMEX60DDU001008693 | LOC106702273[nr] |
| AMEX60DDU001006358 | AMEX60DDU001006358 |
| AMEX60DD047201 | AMEX60DD047201 |
| AMEX60DDU001013811 | AMEX60DDU001013811 |
| AMEX60DD025044 | AMEX60DD025044 |
| AMEX60DD055894 | AMEX60DD055894 |
| AMEX60DD003531 | LRRK1 |
| AMEX60DDU001032403 | AMEX60DDU001032403 |
| AMEX60DDU001039339 | AMEX60DDU001039339 |
| AMEX60DDU001007214 | AMEX60DDU001007214 |
| AMEX60DDU001023799 | UY3_18610[nr] |
| AMEX60DDU001018351 | AMEX60DDU001018351 |
| AMEX60DDU001001367 | AMEX60DDU001001367 |
| AMEX60DDU001006445 | LOC112843718[nr] |
| AMEX60DDU001015334 | AMEX60DDU001015334 |
| AMEX60DD008748 | SMIM29 |
| AMEX60DDU001040796 | AMEX60DDU001040796 |
| AMEX60DD008250 | SRGAP1 |
| AMEX60DD010400 | LOC115466292[nr]\|TRIM39[hs] |
| AMEX60DDU001008612 | AMEX60DDU001008612 |
| AMEX60DDU001008364 | AMEX60DDU001008364 |
| AMEX60DD008143 | ITIH5 |
| AMEX60DDU001005413 | AMEX60DDU001005413 |
| AMEX60DDU001029744 | LOC112543511[nr] |
| AMEX60DDU001001220 | LOC111559199[nr] |
| AMEX60DDU001037870 | AMEX60DDU001037870 |
| AMEX60DDU001031482 | AMEX60DDU001031482 |
| AMEX60DDU001004031 | AMEX60DDU001004031 |
| AMEX60DDU001010619 | LOC102461666[nr] |
| AMEX60DDU001026875 | AMEX60DDU001026875 |
| AMEX60DDU001035388 | AMEX60DDU001035388 |
| AMEX60DD045750 | ZCCHC4 |
| AMEX60DDU001012030 | D9C73_028124[nr] |
| AMEX60DDU001029214 | AMEX60DDU001029214 |
| AMEX60DDU001005429 | AMEX60DDU001005429 |
| AMEX60DDU001035240 | LOC104368861[nr]\|LRRFIP2[hs] |

| | |
|---|---|
| AMEX60DD014218 | AMEX60DD014218 |
| AMEX60DD015635 | AMEX60DD015635 |
| AMEX60DD018931 | AMEX60DD018931 |
| AMEX60DD009998 | AV530_017713[nr] |
| AMEX60DDU001020672 | LOC114569086[nr] |
| AMEX60DDU001025296 | AMEX60DDU001025296 |
| AMEX60DDU001022641 | AMEX60DDU001022641 |
| AMEX60DD048618 | DZIP1[nr] |
| AMEX60DDU001034962 | AMEX60DDU001034962 |
| AMEX60DD001700 | BDH1 |
| AMEX60DDU001032988 | AMEX60DDU001032988 |
| AMEX60DD056555 | LOC106586028[nr] |
| AMEX60DD003024 | AMEX60DD003024 |
| AMEX60DD024372 | LOC115479401[nr]\|RAB1A[hs] |
| AMEX60DD008286 | AMEX60DD008286 |
| AMEX60DD017907 | AMEX60DD017907 |
| AMEX60DDU001013512 | AMEX60DDU001013512 |
| AMEX60DDU001017450 | NAG13[hs] |
| AMEX60DD016275 | AKT1S1 |
| AMEX60DD030859 | ROHU_034995[nr]\|H3-3A[hs] |
| AMEX60DD031845 | LOC115466075[nr] |
| AMEX60DDU001032556 | XELAEV_18000510MG[nr] |
| AMEX60DD036454 | ZNF318 |
| AMEX60DD038937 | EOD39_6952[nr] |
| AMEX60DDU001009927 | AMEX60DDU001009927 |
| AMEX60DD031703 | NDUFB7 |
| AMEX60DDU001031585 | AMEX60DDU001031585 |
| AMEX60DDU001000384 | AMEX60DDU001000384 |
| AMEX60DD004243 | LOC102361187[nr] |
| AMEX60DD025680 | RADIL |
| AMEX60DD051639 | SCD[nr] |
| AMEX60DD004610 | SYT7 |
| AMEX60DD024973 | GNGT1.L[nr]\|GNGT1[hs] |
| AMEX60DD026760 | CEP250 |
| AMEX60DDU001004361 | AMEX60DDU001004361 |
| AMEX60DDU001005325 | LOC107982642[nr] |
| AMEX60DD008596 | KIF21B |
| AMEX60DDU001021946 | LOC106555206[nr] |
| AMEX60DD023028 | ZNF432[nr]\|ZNF268[hs] |
| AMEX60DDU001042209 | AMEX60DDU001042209 |
| AMEX60DD040734 | OPLAH |
| AMEX60DDU001027779 | LOC115478996[nr] |
| AMEX60DDU001029530 | AMEX60DDU001029530 |
| AMEX60DD046521 | PRDM9 |
| AMEX60DD003268 | AMEX60DD003268 |

| | |
|---|---|
| AMEX60DD030791 | ST6GALNAC2 |
| AMEX60DDU001006944 | AMEX60DDU001006944 |
| AMEX60DDU001016026 | AMEX60DDU001016026 |
| AMEX60DD039831 | RPL9 |
| AMEX60DDU001008816 | AMEX60DDU001008816 |
| AMEX60DDU001024088 | AMEX60DDU001024088 |
| AMEX60DD053579 | LOC104940818[nr]\|APLP2[hs] |
| AMEX60DD028426 | ACSS2 |
| AMEX60DDU001008671 | DPX16_14822[nr] |
| AMEX60DDU001022343 | AMEX60DDU001022343 |
| AMEX60DDU001020032 | AMEX60DDU001020032 |
| AMEX60DD015644 | LOC102937281[nr] |
| AMEX60DD034064 | SEC63 |
| AMEX60DDU001006662 | AMEX60DDU001006662 |
| AMEX60DDU001027605 | AMEX60DDU001027605 |
| AMEX60DDU001030236 | AMEX60DDU001030236 |
| AMEX60DD045016 | AMEX60DD045016 |
| AMEX60DD032099 | LOC102351008[nr] |
| AMEX60DD055057 | AMEX60DD055057 |
| AMEX60DDU001015482 | LOC112546943[nr] |
| AMEX60DD003869 | AMEX60DD003869 |
| AMEX60DD032970 | AMEX60DD032970 |
| AMEX60DDU001023826 | AMEX60DDU001023826 |
| AMEX60DD017251 | AMEX60DD017251 |
| AMEX60DD039251 | CNDP2 |
| AMEX60DDU001027479 | AMEX60DDU001027479 |
| AMEX60DD003551 | LOC106098505[nr] |
| AMEX60DD052130 | RCN2 |
| AMEX60DDU001009380 | AMEX60DDU001009380 |
| AMEX60DDU001020007 | AMEX60DDU001020007 |
| AMEX60DDU001019130 | LOC100535543[nr]\|LOC105373926[hs] |
| AMEX60DDU001011177 | AMEX60DDU001011177 |
| AMEX60DDU001035541 | AMEX60DDU001035541 |
| AMEX60DDU001005953 | LOC115088534[nr]\|HARBI1[hs] |
| AMEX60DD005509 | LOC115073184[nr]\|SYAP1[hs] |
| AMEX60DD025899 | CACNA1H |
| AMEX60DDU001037704 | LOC115082689[nr] |
| AMEX60DD042207 | AMEX60DD042207 |
| AMEX60DDU001011752 | AMEX60DDU001011752 |
| AMEX60DDU001015048 | LOC115815316[nr] |
| AMEX60DDU001028296 | AMEX60DDU001028296 |
| AMEX60DD010037 | STAT3 |
| AMEX60DDU001020990 | LOC496091[nr]\|RTL8B[hs] |
| AMEX60DD022242 | LOC101937794[nr]\|CDK6[hs] |
| AMEX60DD005222 | AMMEHE[nr]\|BMP1[hs] |

| | |
| --- | --- |
| AMEX60DDU001015816 | AMEX60DDU001015816 |
| AMEX60DD047085 | AMEX60DD047085 |
| AMEX60DDU001014926 | AMEX60DDU001014926 |
| AMEX60DD040110 | AMEX60DD040110 |
| AMEX60DD013288 | AMEX60DD013288 |
| AMEX60DDU001005083 | AMEX60DDU001005083 |
| AMEX60DD011961 | SNAP23 |
| AMEX60DD012258 | AMEX60DD012258 |
| AMEX60DDU001024378 | GSONMT00075673001[nr] |
| AMEX60DD022318 | TSC22D3 |
| AMEX60DDU001030622 | AMEX60DDU001030622 |
| AMEX60DDU001015219 | LOC115354547[nr] |
| AMEX60DD038998 | AMEX60DD038998 |
| AMEX60DDU001034599 | LOC115076916[nr] |
| AMEX60DD050258 | TOR2A |
| AMEX60DD003559 | AMEX60DD003559 |
| AMEX60DDU001004868 | AMEX60DDU001004868 |
| AMEX60DDU001008252 | AMEX60DDU001008252 |
| AMEX60DDU001041487 | AMEX60DDU001041487 |
| AMEX60DD022848 | LOC115094016[nr]\|POLR1D[hs] |
| AMEX60DDU001036555 | AMEX60DDU001036555 |
| AMEX60DDU001008412 | AMEX60DDU001008412 |
| AMEX60DD017895 | AMEX60DD017895 |
| AMEX60DDU001030477 | AMEX60DDU001030477 |
| AMEX60DDU001031889 | LOC115469710[nr] |
| AMEX60DDU001001020 | AMEX60DDU001001020 |
| AMEX60DDU001042252 | AMEX60DDU001042252 |
| AMEX60DDU001026337 | LOC111188456[nr] |
| AMEX60DD037859 | LOC102569554[nr]\|TCAF2[hs] |
| AMEX60DD013290 | AMEX60DD013290 |
| AMEX60DDU001042195 | AMEX60DDU001042195 |
| AMEX60DDU001040021 | AMEX60DDU001040021 |
| AMEX60DDU001032139 | AMEX60DDU001032139 |
| AMEX60DDU001006213 | BBIP1[nr] |
| AMEX60DD044829 | INTU |
| AMEX60DDU001040503 | AMEX60DDU001040503 |
| AMEX60DD034684 | ARHGAP18 |
| AMEX60DDU001014289 | LOC115370421[nr] |
| AMEX60DD026105 | AMEX60DD026105 |
| AMEX60DDU001017504 | AMEX60DDU001017504 |
| AMEX60DD016356 | DHDH |
| AMEX60DDU001011524 | AMEX60DDU001011524 |
| AMEX60DD023371 | RPN1 |
| AMEX60DD054022 | EI24 |
| AMEX60DDU001018142 | AMEX60DDU001018142 |

| | |
|---|---|
| AMEX60DDU001035600 | AMEX60DDU001035600 |
| AMEX60DDU001002217 | AMEX60DDU001002217 |
| AMEX60DDU001003275 | AMEX60DDU001003275 |
| AMEX60DD046435 | LOC115087755[nr] |
| AMEX60DDU001005284 | AMEX60DDU001005284 |
| AMEX60DDU001018406 | AS27_03456[nr] |
| AMEX60DD019418 | LOC115099706[nr]\|FREM1[hs] |
| AMEX60DDU001003840 | AMEX60DDU001003840 |
| AMEX60DD034760 | LOC102362582[nr] |
| AMEX60DDU001002704 | AMEX60DDU001002704 |
| AMEX60DD012714 | AMEX60DD012714 |
| AMEX60DD016887 | USF1 |
| AMEX60DD020969 | AMEX60DD020969 |
| AMEX60DD024493 | LOC113912202[nr] |
| AMEX60DDU001016147 | AMEX60DDU001016147 |
| AMEX60DDU001032541 | AMEX60DDU001032541 |
| AMEX60DD051550 | EMC1 |
| AMEX60DD043251 | FRMD3 |
| AMEX60DD048279 | CUL4A |
| AMEX60DD052609 | AMEX60DD052609 |
| AMEX60DDU001028779 | AMEX60DDU001028779 |
| AMEX60DDU001018797 | AMEX60DDU001018797 |
| AMEX60DDU001041773 | AMEX60DDU001041773 |
| AMEX60DD041360 | CD72[nr] |
| AMEX60DDU001027103 | AMEX60DDU001027103 |
| AMEX60DD014437 | AMEX60DD014437 |
| AMEX60DDU001022602 | AMEX60DDU001022602 |
| AMEX60DD047184 | ERG |
| AMEX60DD024450 | LOC115100685[nr]\|PRSS16[hs] |
| AMEX60DDU001001448 | AMEX60DDU001001448 |
| AMEX60DD046691 | C4ORF47.L[nr]\|C4ORF47[hs] |
| AMEX60DDU001000293 | AMEX60DDU001000293 |
| AMEX60DD043058 | FANCC[nr] |
| AMEX60DDU001037825 | AMEX60DDU001037825 |
| AMEX60DD002843 | PDLIM2 |
| AMEX60DDU001016339 | AMEX60DDU001016339 |
| AMEX60DDU001029912 | LOC114595149[nr] |
| AMEX60DD038505 | DUI87_08406[nr]\|KIF13A[hs] |
| AMEX60DD000583 | SBNO1[nr]\|FLJ10833[hs] |
| AMEX60DD037542 | AMEX60DD037542 |
| AMEX60DD031643 | AMEX60DD031643 |
| AMEX60DD048592 | AMEX60DD048592 |
| AMEX60DD055041 | PARPI_0023547[nr] |
| AMEX60DD027739 | AMEX60DD027739 |
| AMEX60DDU001011294 | HS2ST1[nr] |

| | |
|---|---|
| AMEX60DDU001010340 | AMEX60DDU001010340 |
| AMEX60DDU001041817 | AMEX60DDU001041817 |
| AMEX60DD010318 | AMEX60DD010318 |
| AMEX60DDU001015962 | LOC115381268[nr] |
| AMEX60DDU001032039 | AMEX60DDU001032039 |
| AMEX60DDU001038523 | AMEX60DDU001038523 |
| AMEX60DDU001018423 | AMEX60DDU001018423 |
| AMEX60DDU001032420 | AMEX60DDU001032420 |
| AMEX60DDU001001476 | AMEX60DDU001001476 |
| AMEX60DDU001015222 | AMEX60DDU001015222 |
| AMEX60DD046265 | PAIP2B |
| AMEX60DDU001031869 | AMEX60DDU001031869 |
| AMEX60DD054144 | ZZEF1 |
| AMEX60DDU001036608 | AMEX60DDU001036608 |
| AMEX60DDU001014390 | AMEX60DDU001014390 |
| AMEX60DD052348 | D4764_0154770[nr]\|RPS10[hs] |
| AMEX60DD014805 | MRPL9 |
| AMEX60DDU001036984 | AMEX60DDU001036984 |
| AMEX60DD001564 | LOC112547415[nr]\|EIF5A[hs] |
| AMEX60DD035669 | LOC104159797[nr]\|ACYP2[hs] |
| AMEX60DD049042 | AMEX60DD049042 |
| AMEX60DDU001020456 | AMEX60DDU001020456 |
| AMEX60DDU001025378 | LOC115401513[nr] |
| AMEX60DD031873 | LOC115466066[nr]\|ICAM5[hs] |
| AMEX60DD055408 | BARD1 |
| AMEX60DDU001037090 | AMEX60DDU001037090 |
| AMEX60DDU001010766 | AMEX60DDU001010766 |
| AMEX60DDU001012917 | LOC115401513[nr] |
| AMEX60DD039400 | FAM210A.L[nr]\|FAM210A[hs] |
| AMEX60DD056626 | LOC114793027[nr]\|ZNF470[hs] |
| AMEX60DDU001038559 | AMEX60DDU001038559 |
| AMEX60DDU001026225 | AMEX60DDU001026225 |
| AMEX60DD043239 | AMEX60DD043239 |
| AMEX60DD048317 | EPHA3 |
| AMEX60DDU001040054 | AMEX60DDU001040054 |
| AMEX60DD045365 | AMEX60DD045365 |
| AMEX60DDU001020393 | AMEX60DDU001020393 |
| AMEX60DD050215 | AMEX60DD050215 |
| AMEX60DD010197 | NFE2L1 |
| AMEX60DDU001015432 | AMEX60DDU001015432 |
| AMEX60DDU001037762 | AMEX60DDU001037762 |
| AMEX60DD050453 | AMEX60DD050453 |
| AMEX60DD017685 | AMEX60DD017685 |
| AMEX60DD029473 | AMEX60DD029473 |
| AMEX60DD035344 | AMEX60DD035344 |

| | |
|---|---|
| AMEX60DD042045 | AMEX60DD042045 |
| AMEX60DD055578 | AMEX60DD055578 |
| AMEX60DDU001025713 | AMEX60DDU001025713 |
| AMEX60DDU001004309 | AMEX60DDU001004309 |
| AMEX60DDU001010367 | AMEX60DDU001010367 |
| AMEX60DDU001019437 | AMEX60DDU001019437 |
| AMEX60DDU001023154 | AMEX60DDU001023154 |
| AMEX60DDU001037875 | AMEX60DDU001037875 |
| AMEX60DD023498 | PLXND1 |
| AMEX60DDU001037355 | AMEX60DDU001037355 |
| AMEX60DD055249 | AMEX60DD055249 |
| AMEX60DDU001004225 | AMEX60DDU001004225 |
| AMEX60DD045765 | SOD3[nr] |
| AMEX60DD039281 | E1301_TTI005140[nr] |
| AMEX60DDU001005456 | LOC107125165[nr] |
| AMEX60DD025755 | AMEX60DD025755 |
| AMEX60DD041382 | AMEX60DD041382 |
| AMEX60DDU001014874 | AMEX60DDU001014874 |
| AMEX60DD010246 | AMEX60DD010246 |
| AMEX60DD004853 | OVCH2[nr]\|OVCH1[hs] |
| AMEX60DD009487 | CPNE6 |
| AMEX60DDU001009950 | AMEX60DDU001009950 |
| AMEX60DD031355 | AMEX60DD031355 |
| AMEX60DD048686 | XELAEV_18005991MG[nr] |
| AMEX60DD037307 | AMEX60DD037307 |
| AMEX60DD026270 | STUB1 |
| AMEX60DD035070 | AMEX60DD035070 |
| AMEX60DD050402 | POMT1 |
| AMEX60DD025660 | AMEX60DD025660 |
| AMEX60DDU001041383 | AMEX60DDU001041383 |
| AMEX60DD035970 | LOC112543511[nr] |
| AMEX60DDU001022163 | AMEX60DDU001022163 |
| AMEX60DDU001005660 | AMEX60DDU001005660 |
| AMEX60DDU001041621 | AMEX60DDU001041621 |
| AMEX60DD045374 | RWDD4 |
| AMEX60DD001568 | SLC2A2[hs] |
| AMEX60DD039029 | LOC115361035[nr]\|MSANTD3[hs] |
| AMEX60DD012964 | AMEX60DD012964 |
| AMEX60DD016414 | AMEX60DD016414 |
| AMEX60DD017337 | AMEX60DD017337 |
| AMEX60DD018775 | AMEX60DD018775 |
| AMEX60DDU001035899 | AMEX60DDU001035899 |
| AMEX60DDU001014995 | LOC112545447[nr] |
| AMEX60DD004707 | AB205_0141210[nr]\|USP24[hs] |
| AMEX60DD016571 | AMEX60DD016571 |

| | |
| --- | --- |
| AMEX60DD055279 | VPS8 |
| AMEX60DDU001014530 | AMEX60DDU001014530 |
| AMEX60DDU001040565 | AMEX60DDU001040565 |
| AMEX60DD011795 | LOC111947684[nr] |
| AMEX60DD032013 | SMARCA4 |
| AMEX60DD019246 | AMEX60DD019246 |
| AMEX60DD051840 | AMEX60DD051840 |
| AMEX60DDU001019208 | AMEX60DDU001019208 |
| AMEX60DD006158 | HPCAL4 |
| AMEX60DD049788 | COPB2 |
| AMEX60DDU001013778 | AMEX60DDU001013778 |
| AMEX60DD030316 | NUDCD2 |
| AMEX60DDU001031321 | AMEX60DDU001031321 |
| AMEX60DD018591 | LOC115472904[nr] |
| AMEX60DDU001028832 | AMEX60DDU001028832 |
| AMEX60DD017508 | LOC116244058[nr]\|NAT1[hs] |
| AMEX60DD009982 | ROHU_026682[nr] |
| AMEX60DDU001029499 | AMEX60DDU001029499 |
| AMEX60DDU001018923 | LOC115099594[nr] |
| AMEX60DDU001026204 | AMEX60DDU001026204 |
| AMEX60DDU001028309 | AMEX60DDU001028309 |
| AMEX60DDU001018284 | AMEX60DDU001018284 |
| AMEX60DDU001024811 | AMEX60DDU001024811 |
| AMEX60DDU001026103 | AMEX60DDU001026103 |
| AMEX60DDU001033931 | AMEX60DDU001033931 |
| AMEX60DD022897 | LOC114595135[nr]\|ZNF268[hs] |
| AMEX60DDU001021757 | LOC115372353[nr]\|LOC105373926[hs] |
| AMEX60DD002885 | IKBKB |
| AMEX60DD031561 | LOC104535489[nr]\|ZNF180[hs] |
| AMEX60DD027065 | ZNF512B |
| AMEX60DDU001002758 | LOC112547415[nr] |
| AMEX60DD012259 | MIPOL1 |
| AMEX60DD034252 | AMEX60DD034252 |
| AMEX60DD008096 | TUBAL3.1.S[nr]\|TUBA4A[hs] |
| AMEX60DDU001036080 | AMEX60DDU001036080 |
| AMEX60DD000673 | PPP1CC |
| AMEX60DDU001035539 | AMEX60DDU001035539 |
| AMEX60DD000923 | LOC115073459[nr] |
| AMEX60DD000417 | SMPD4 |
| AMEX60DD006871 | AMEX60DD006871 |
| AMEX60DD049789 | COPB2 |
| AMEX60DDU001031331 | PARPI_0009853[nr] |
| AMEX60DD042435 | AMEX60DD042435 |
| AMEX60DD023397 | AMEX60DD023397 |
| AMEX60DDU001013907 | LOC112543511[nr] |

| | |
|---|---|
| AMEX60DDU001014074 | AMEX60DDU001014074 |
| AMEX60DD046950 | GSK3B |
| AMEX60DD030952 | SLC9A3R1 |
| AMEX60DD014834 | LOC102361187[nr]\|RIT1[hs] |
| AMEX60DD047511 | AMEX60DD047511 |
| AMEX60DDU001003385 | AMEX60DDU001003385 |
| AMEX60DDU001021826 | GSONMT00049788001[nr] |
| AMEX60DD030899 | GRB2 |
| AMEX60DD026691 | DR999_PMT21204[nr]\|A2M[hs] |
| AMEX60DDU001032830 | AMEX60DDU001032830 |
| AMEX60DD015266 | AMEX60DD015266 |
| AMEX60DD034498 | TTC13 |
| AMEX60DDU001024272 | AMEX60DDU001024272 |
| AMEX60DD051146 | LOC112545447[nr] |
| AMEX60DDU001003790 | D9C73_028124[nr] |
| AMEX60DDU001036425 | DPX16_12726[nr] |
| AMEX60DD056224 | AMEX60DD056224 |
| AMEX60DD047652 | AMEX60DD047652 |
| AMEX60DD015723 | ISG20L2 |
| AMEX60DDU001019845 | AMEX60DDU001019845 |
| AMEX60DD009107 | LOC105357518[nr] |
| AMEX60DD034045 | SESN1 |
| AMEX60DD038372 | LOC114649389[nr]\|FAM200B[hs] |
| AMEX60DD028633 | LPIN3[nr]\|LPIN1[hs] |
| AMEX60DDU001004813 | AMEX60DDU001004813 |
| AMEX60DDU001035740 | AMEX60DDU001035740 |
| AMEX60DDU001007408 | AMEX60DDU001007408 |
| AMEX60DDU001023694 | LOC115168783[nr] |
| AMEX60DDU001029612 | AMEX60DDU001029612 |
| AMEX60DDU001000676 | AMEX60DDU001000676 |
| AMEX60DDU001011517 | PEG10[nr] |
| AMEX60DDU001040724 | AMEX60DDU001040724 |
| AMEX60DD018657 | LOC112547415[nr]\|STX6[hs] |
| AMEX60DDU001036507 | LOC115372353[nr] |
| AMEX60DDU001008687 | LOC113069710[nr] |
| AMEX60DDU001039528 | AMEX60DDU001039528 |
| AMEX60DD047807 | AMEX60DD047807 |
| AMEX60DD052093 | AP5B1 |
| AMEX60DDU001022096 | AMEX60DDU001022096 |
| AMEX60DDU001017884 | AMEX60DDU001017884 |
| AMEX60DDU001027569 | AMEX60DDU001027569 |
| AMEX60DD027419 | LOC100336617[nr] |
| AMEX60DDU001026914 | AMEX60DDU001026914 |
| AMEX60DDU001022474 | AMEX60DDU001022474 |
| AMEX60DD054845 | LOC115096739[nr]\|TLCD1[hs] |

| | |
| --- | --- |
| AMEX60DD039791 | CHD7 |
| AMEX60DDU001033740 | LOC111190061[nr] |
| AMEX60DDU001041367 | VPS4A[hs] |
| AMEX60DD032724 | EPHX2 |
| AMEX60DDU001024364 | AMEX60DDU001024364 |
| AMEX60DDU001020818 | AMEX60DDU001020818 |
| AMEX60DD055863 | TNFAIP6 |
| AMEX60DDU001039183 | AMEX60DDU001039183 |
| AMEX60DDU001026417 | LOC115086022[nr] |
| AMEX60DDU001006777 | ROHU_019343[nr]\|ENV[hs] |
| AMEX60DDU001016182 | AMEX60DDU001016182 |
| AMEX60DD050292 | AMEX60DD050292 |
| AMEX60DDU001027156 | AMEX60DDU001027156 |
| AMEX60DD042436 | LOC103808246[nr]\|TNPO1[hs] |
| AMEX60DDU001019391 | AMEX60DDU001019391 |
| AMEX60DD011220 | BTBD7 |
| AMEX60DD000725 | LOC102733047[nr]\|USP30[hs] |
| AMEX60DDU001001050 | AMEX60DDU001001050 |
| AMEX60DD036458 | ZNF318 |
| AMEX60DDU001024209 | AMEX60DDU001024209 |
| AMEX60DD052313 | UBR4 |
| AMEX60DDU001026630 | AMEX60DDU001026630 |
| AMEX60DDU001041114 | AMEX60DDU001041114 |
| AMEX60DDU001032976 | AMEX60DDU001032976 |
| AMEX60DDU001007308 | AMEX60DDU001007308 |
| AMEX60DDU001010697 | AMEX60DDU001010697 |
| AMEX60DD008395 | AMEX60DD008395 |
| AMEX60DDU001041039 | AMEX60DDU001041039 |
| AMEX60DDU001028895 | AMEX60DDU001028895 |
| AMEX60DDU001011004 | AMEX60DDU001011004 |
| AMEX60DDU001023978 | AMEX60DDU001023978 |
| AMEX60DD001136 | AMEX60DD001136 |
| AMEX60DDU001011310 | AMEX60DDU001011310 |
| AMEX60DD040081 | IFT57 |
| AMEX60DD049470 | PDGFD |
| AMEX60DD039309 | LOC109283884[nr]\|RTTN[hs] |
| AMEX60DD036229 | LOC112547415[nr] |
| AMEX60DDU001026249 | AMEX60DDU001026249 |
| AMEX60DDU001003417 | AMEX60DDU001003417 |
| AMEX60DD002946 | ZMAT4 |
| AMEX60DDU001031287 | AMEX60DDU001031287 |
| AMEX60DD011486 | DLGAP5 |
| AMEX60DDU001002400 | LOC115777146[nr] |
| AMEX60DDU001012330 | AMEX60DDU001012330 |
| AMEX60DD033198 | ANTXR2[nr] |

| | |
| --- | --- |
| AMEX60DDU001006958 | AMEX60DDU001006958 |
| AMEX60DD003984 | FAM219B |
| AMEX60DDU001001385 | AMEX60DDU001001385 |
| AMEX60DD019512 | AMEX60DD019512 |
| AMEX60DDU001009887 | LOC112117576[nr] |
| AMEX60DDU001010297 | AMEX60DDU001010297 |
| AMEX60DD034937 | SFT2D1 |
| AMEX60DD031199 | LOC112105506[nr]\|ABCA8[hs] |
| AMEX60DD037821 | AMEX60DD037821 |
| AMEX60DD003614 | LOC107076888[nr]\|CDC42SE2[hs] |
| AMEX60DD009325 | AMEX60DD009325 |
| AMEX60DDU001011671 | LOC115460730[nr] |
| AMEX60DDU001001335 | AMEX60DDU001001335 |
| AMEX60DDU001032675 | AMEX60DDU001032675 |
| AMEX60DDU001033912 | AMEX60DDU001033912 |
| AMEX60DD020682 | GET4 |
| AMEX60DD003454 | AMEX60DD003454 |
| AMEX60DDU001005238 | LOC568735[nr] |
| AMEX60DDU001040439 | AMEX60DDU001040439 |
| AMEX60DDU001037063 | AMEX60DDU001037063 |
| AMEX60DD030630 | PPDPF |
| AMEX60DD038210 | PPP4R1 |
| AMEX60DDU001024520 | AMEX60DDU001024520 |
| AMEX60DDU001006792 | AMEX60DDU001006792 |
| AMEX60DDU001040047 | LOC115077192[nr] |
| AMEX60DD025355 | WDR74 |
| AMEX60DDU001006659 | AMEX60DDU001006659 |
| AMEX60DD032874 | LOC102371230[nr]\|TDH[hs] |
| AMEX60DD013920 | AMEX60DD013920 |
| AMEX60DD017230 | AMEX60DD017230 |
| AMEX60DD022039 | AMEX60DD022039 |
| AMEX60DD023245 | AMEX60DD023245 |
| AMEX60DD006592 | LOC102095807[nr]\|C12ORF4[hs] |
| AMEX60DD035490 | CFAP61 |
| AMEX60DD055736 | LOC115093624[nr]\|SCN2A[hs] |
| AMEX60DDU001004227 | AMEX60DDU001004227 |
| AMEX60DDU001024311 | AMEX60DDU001024311 |
| AMEX60DD045788 | PACRGL |
| AMEX60DDU001023508 | AMEX60DDU001023508 |
| AMEX60DDU001003982 | AMEX60DDU001003982 |
| AMEX60DDU001018263 | AMEX60DDU001018263 |
| AMEX60DDU001033670 | LOC102351810[nr] |
| AMEX60DD028388 | TPT1 |
| AMEX60DD020195 | AMEX60DD020195 |
| AMEX60DDU001021633 | AMEX60DDU001021633 |

| | |
| --- | --- |
| AMEX60DD000254 | CLTCL1[nr]\|CLTC[hs] |
| AMEX60DD016073 | LOC102461666[nr] |
| AMEX60DDU001042221 | LOC104942223[nr] |
| AMEX60DDU001024541 | LOC115401513[nr] |
| AMEX60DDU001006291 | AMEX60DDU001006291 |
| AMEX60DDU001031024 | LOC115422500[nr]\|HARBI1[hs] |
| AMEX60DDU001039200 | AMEX60DDU001039200 |
| AMEX60DDU001024495 | AMEX60DDU001024495 |
| AMEX60DDU001009018 | AMEX60DDU001009018 |
| AMEX60DDU001020879 | LOC102461666[nr] |
| AMEX60DDU001013752 | AMEX60DDU001013752 |
| AMEX60DDU001002253 | LOC112842973[nr] |
| AMEX60DD028053 | LOC115094349[nr] |
| AMEX60DDU001021875 | AMEX60DDU001021875 |
| AMEX60DDU001023376 | AMEX60DDU001023376 |
| AMEX60DDU001041277 | AMEX60DDU001041277 |
| AMEX60DDU001033025 | AMEX60DDU001033025 |
| AMEX60DD044462 | XB5909790.S[nr] |
| AMEX60DD009932 | AMEX60DD009932 |
| AMEX60DD056630 | LOC114789697[nr] |
| AMEX60DD025146 | LOC106704703[nr]\|TMEM121[hs] |
| AMEX60DD001079 | TESC |
| AMEX60DD016142 | AMEX60DD016142 |
| AMEX60DD003014 | RPL35A |
| AMEX60DD011047 | ATP5MPL[nr] |
| AMEX60DD004652 | AMEX60DD004652 |
| AMEX60DD036514 | AMEX60DD036514 |
| AMEX60DDU001024373 | LOC115384260[nr] |
| AMEX60DD000045 | TMEM132B[nr]\|KIAA1786[hs] |
| AMEX60DD055450 | LRRFIP2[hs] |
| AMEX60DDU001034875 | UY3_00081[nr] |
| AMEX60DDU001031444 | AMEX60DDU001031444 |
| AMEX60DD005109 | SEAAT2A[nr]\|SLC1A2[hs] |
| AMEX60DDU001012719 | AMEX60DDU001012719 |
| AMEX60DD026002 | AMEX60DD026002 |
| AMEX60DDU001002498 | AMEX60DDU001002498 |
| AMEX60DD031440 | PGS1 |
| AMEX60DD005077 | FBXO3 |
| AMEX60DD041334 | AMEX60DD041334 |
| AMEX60DDU001018249 | AMEX60DDU001018249 |
| AMEX60DD045922 | KIAA0232 |
| AMEX60DDU001000581 | LOC112546540[nr] |
| AMEX60DD041192 | AMEX60DD041192 |
| AMEX60DD043155 | MAMDC2 |
| AMEX60DD010943 | MR1[hs] |

| | |
|---|---|
| AMEX60DD054603 | USP32[nr] |
| AMEX60DDU001007439 | AMEX60DDU001007439 |
| AMEX60DD019830 | AMEX60DD019830 |
| AMEX60DDU001035536 | AMEX60DDU001035536 |
| AMEX60DD012060 | MAX |
| AMEX60DD051343 | PLCH2 |
| AMEX60DDU001038542 | LOC109200410[nr]\|LOC105373926[hs] |
| AMEX60DD032381 | WWOX |
| AMEX60DD009493 | AMEX60DD009493 |
| AMEX60DDU001013812 | DLA_IT04070[nr] |
| AMEX60DDU001035447 | AMEX60DDU001035447 |
| AMEX60DD011353 | PPP2R5C |
| AMEX60DDU001037504 | LOC115472519[nr] |
| AMEX60DDU001034901 | AMEX60DDU001034901 |
| AMEX60DDU001011527 | AMEX60DDU001011527 |
| AMEX60DDU001026313 | AMEX60DDU001026313 |
| AMEX60DDU001040850 | AMEX60DDU001040850 |
| AMEX60DDU001026340 | LOC102461666[nr] |
| AMEX60DD002706 | AMEX60DD002706 |
| AMEX60DDU001033055 | AMEX60DDU001033055 |
| AMEX60DDU001005764 | EIF2B2[nr] |
| AMEX60DDU001033851 | AMEX60DDU001033851 |
| AMEX60DDU001022894 | AMEX60DDU001022894 |
| AMEX60DDU001005586 | LOC115096209[nr]\|HARBI1[hs] |
| AMEX60DD024620 | LTBP4 |
| AMEX60DDU001013510 | AMEX60DDU001013510 |
| AMEX60DDU001028830 | AMEX60DDU001028830 |
| AMEX60DDU001031152 | AMEX60DDU001031152 |
| AMEX60DD016959 | PHLPP2 |
| AMEX60DDU001037735 | AMEX60DDU001037735 |
| AMEX60DDU001021905 | AMEX60DDU001021905 |
| AMEX60DD009842 | HEXIM1 |
| AMEX60DD013079 | RNF227[nr] |
| AMEX60DDU001012904 | AMEX60DDU001012904 |
| AMEX60DD005646 | LOC100936752[nr] |
| AMEX60DDU001021484 | AMEX60DDU001021484 |
| AMEX60DDU001017527 | AMEX60DDU001017527 |
| AMEX60DD016423 | ZNF628 |
| AMEX60DD001071 | AMEX60DD001071 |
| AMEX60DDU001032886 | AMEX60DDU001032886 |
| AMEX60DDU001012522 | AMEX60DDU001012522 |
| AMEX60DDU001024907 | AMEX60DDU001024907 |
| AMEX60DDU001001368 | AB205_0045360[nr] |
| AMEX60DD038269 | AMEX60DD038269 |
| AMEX60DD042458 | H920_10878[nr]\|GTF2H2[hs] |

| | |
|---|---|
| AMEX60DDU001025719 | AMEX60DDU001025719 |
| AMEX60DD024850 | MARK4 |
| AMEX60DDU001041618 | AMEX60DDU001041618 |
| AMEX60DDU001032235 | AMEX60DDU001032235 |
| AMEX60DDU001033715 | LOC106930792[nr] |
| AMEX60DD035812 | MACROD2 |
| AMEX60DDU001031876 | LOC108698892[nr]\|LOC105373926[hs] |
| AMEX60DD032481 | LOC108803380[nr]\|ZNF568[hs] |
| AMEX60DDU001040683 | AMEX60DDU001040683 |
| AMEX60DDU001007247 | AB205_0057170[nr]\|ROCK1[hs] |
| AMEX60DD021507 | USP7[hs] |
| AMEX60DDU001020272 | AMEX60DDU001020272 |
| AMEX60DDU001027176 | LOC107375903[nr] |
| AMEX60DD007463 | AMEX60DD007463 |
| AMEX60DD014313 | DAPK3 |
| AMEX60DDU001025510 | LOC109070583[nr] |
| AMEX60DD005034 | AMEX60DD005034 |
| AMEX60DD021639 | AMEX60DD021639 |
| AMEX60DDU001019789 | AMEX60DDU001019789 |
| AMEX60DD056724 | LOC102932778[nr]\|ZNF160[hs] |
| AMEX60DD044085 | RCHY1 |
| AMEX60DD040018 | AMEX60DD040018 |
| AMEX60DD026801 | AMEX60DD026801 |
| AMEX60DDU001040407 | AMEX60DDU001040407 |
| AMEX60DDU001034485 | AMEX60DDU001034485 |
| AMEX60DD041269 | AMEX60DD041269 |
| AMEX60DDU001024173 | AMEX60DDU001024173 |
| AMEX60DDU001009411 | AMEX60DDU001009411 |
| AMEX60DDU001036577 | DPX16_0184[nr] |
| AMEX60DDU001020464 | AMEX60DDU001020464 |
| AMEX60DD049298 | MTIF3 |
| AMEX60DDU001031126 | AMEX60DDU001031126 |
| AMEX60DD029303 | POLR2F |
| AMEX60DD049714 | AQP11 |
| AMEX60DDU001037884 | LOC112545658[nr] |
| AMEX60DD036508 | SLC29A1 |
| AMEX60DD047676 | CYBB.L[nr]\|CYBB[hs] |
| AMEX60DDU001016748 | AMEX60DDU001016748 |
| AMEX60DD055809 | AMEX60DD055809 |
| AMEX60DDU001037885 | AMEX60DDU001037885 |
| AMEX60DD037901 | LOC109111473[nr]\|SELENOT[hs] |
| AMEX60DDU001038173 | AMEX60DDU001038173 |
| AMEX60DDU001019352 | AMEX60DDU001019352 |
| AMEX60DD033837 | LOC102364128[nr]\|VIM[hs] |
| AMEX60DD035281 | AMEX60DD035281 |

| | |
|---|---|
| AMEX60DD025248 | AMEX60DD025248 |
| AMEX60DD050822 | TNC |
| AMEX60DDU001029625 | AMEX60DDU001029625 |
| AMEX60DDU001006586 | EBF1 |
| AMEX60DDU001007140 | AMEX60DDU001007140 |
| AMEX60DD029483 | AMEX60DD029483 |
| AMEX60DD052511 | LOC115095736[nr]\|CH25H[hs] |
| AMEX60DD040260 | RIMS2 |
| AMEX60DDU001009208 | AMEX60DDU001009208 |
| AMEX60DD044804 | AMEX60DD044804 |
| AMEX60DDU001016074 | LOC114595149[nr]\|NAG13[hs] |
| AMEX60DD012013 | PACS2 |
| AMEX60DDU001005287 | AMEX60DDU001005287 |
| AMEX60DDU001021469 | LOC108265779[nr] |
| AMEX60DD009875 | LOC105357518[nr] |
| AMEX60DDU001040897 | AMEX60DDU001040897 |
| AMEX60DD007523 | GTSE1 |
| AMEX60DDU001041790 | CIAO2A |
| AMEX60DDU001038512 | AMEX60DDU001038512 |
| AMEX60DDU001028118 | LOC108785065[nr] |
| AMEX60DD037442 | MCF2 |
| AMEX60DD041220 | PARPI_0021833[nr] |
| AMEX60DDU001022997 | AMEX60DDU001022997 |
| AMEX60DD045832 | LOC101935553[nr] |
| AMEX60DD036654 | PRPF40A |
| AMEX60DD044886 | KIAA1109[hs] |
| AMEX60DDU001015403 | WDR76 |
| AMEX60DDU001002656 | AMEX60DDU001002656 |
| AMEX60DDU001031934 | LOC110523276[nr]\|FLJ43789[hs] |
| AMEX60DD030958 | LOC115478996[nr] |
| AMEX60DD026958 | DIDO1 |
| AMEX60DDU001018657 | PEG10[nr] |
| AMEX60DDU001033307 | AMEX60DDU001033307 |
| AMEX60DDU001032116 | AMEX60DDU001032116 |
| AMEX60DD042289 | CENPH |
| AMEX60DDU001032903 | AMEX60DDU001032903 |
| AMEX60DD039921 | ELOC |
| AMEX60DDU001004260 | LOC106706602[nr] |
| AMEX60DD046970 | AMEX60DD046970 |
| AMEX60DDU001030119 | AMEX60DDU001030119 |
| AMEX60DD003538 | CHSY1 |
| AMEX60DD002876 | LOC112547415[nr] |
| AMEX60DDU001014302 | AMEX60DDU001014302 |
| AMEX60DDU001003099 | LOC112543511[nr] |
| AMEX60DDU001036216 | LOC115384260[nr] |

| | |
|---|---|
| AMEX60DDU001012420 | AMEX60DDU001012420 |
| AMEX60DD032253 | AMEX60DD032253 |
| AMEX60DDU001017414 | AMEX60DDU001017414 |
| AMEX60DD004475 | TOLLIP |
| AMEX60DD042483 | LOC115459311[nr]\|RASGRF2[hs] |
| AMEX60DDU001036900 | AMEX60DDU001036900 |
| AMEX60DD050875 | AMEX60DD050875 |
| AMEX60DD000864 | TCHP |
| AMEX60DD031358 | RNF213 |
| AMEX60DDU001017763 | AMEX60DDU001017763 |
| AMEX60DDU001025117 | LOC112547415[nr] |
| AMEX60DD002309 | RYK |
| AMEX60DD038332 | SLC35B3 |
| AMEX60DDU001022806 | LOC114024099[nr]\|ZNF71[hs] |
| AMEX60DD043557 | HNRNPDL |
| AMEX60DD043588 | GTF2E2 |
| AMEX60DDU001035391 | AMEX60DDU001035391 |
| AMEX60DDU001007637 | AMEX60DDU001007637 |
| AMEX60DD054748 | TAX1BP3 |
| AMEX60DDU001012407 | AMEX60DDU001012407 |
| AMEX60DDU001021462 | AMEX60DDU001021462 |
| AMEX60DD015561 | AMEX60DD015561 |
| AMEX60DD034641 | AMEX60DD034641 |
| AMEX60DDU001003264 | AMEX60DDU001003264 |
| AMEX60DDU001029050 | ROHU_009640[nr] |
| AMEX60DD009971 | AMEX60DD009971 |
| AMEX60DDU001027952 | AMEX60DDU001027952 |
| AMEX60DD037263 | LOC496342[nr]\|COMMD5[hs] |
| AMEX60DDU001032325 | AMEX60DDU001032325 |
| AMEX60DDU001016195 | AMEX60DDU001016195 |
| AMEX60DDU001031786 | AMEX60DDU001031786 |
| AMEX60DD054924 | SERPINF1 |
| AMEX60DD028440 | CIB84_000861[nr]\|CHD6[hs] |
| AMEX60DDU001038963 | AMEX60DDU001038963 |
| AMEX60DDU001024577 | AMEX60DDU001024577 |
| AMEX60DDU001038668 | AMEX60DDU001038668 |
| AMEX60DDU001033054 | AMEX60DDU001033054 |
| AMEX60DDU001008834 | AMEX60DDU001008834 |
| AMEX60DD038024 | AMEX60DD038024 |
| AMEX60DDU001016050 | ABCC3 |
| AMEX60DD000173 | ANKLE2 |
| AMEX60DDU001016504 | AMEX60DDU001016504 |
| AMEX60DDU001039658 | AMEX60DDU001039658 |
| AMEX60DDU001024037 | AMEX60DDU001024037 |
| AMEX60DD012639 | SLC25A11 |

| | |
|---|---|
| AMEX60DD041120 | LOC112551687[nr] |
| AMEX60DDU001027007 | AMEX60DDU001027007 |
| AMEX60DD002052 | LOC115370421[nr] |
| AMEX60DDU001038549 | AMEX60DDU001038549 |
| AMEX60DD024242 | LOC111646807[nr]\|APEH[hs] |
| AMEX60DDU001011621 | AMEX60DDU001011621 |
| AMEX60DD018632 | AMEX60DD018632 |
| AMEX60DDU001003851 | LOC115470720[nr] |
| AMEX60DDU001036658 | AMEX60DDU001036658 |
| AMEX60DDU001038770 | AMEX60DDU001038770 |
| AMEX60DD024138 | DAG1 |
| AMEX60DD056101 | HSPBAP1 |
| AMEX60DD020160 | AMEX60DD020160 |
| AMEX60DDU001000490 | AMEX60DDU001000490 |
| AMEX60DD018528 | DDR2 |
| AMEX60DDU001027795 | AMEX60DDU001027795 |
| AMEX60DDU001030854 | IP6K3[nr] |
| AMEX60DD051590 | AMEX60DD051590 |
| AMEX60DD027504 | SNX21 |
| AMEX60DDU001023289 | LOC115251112[nr]\|ERV3-2[hs] |
| AMEX60DDU001026036 | D4764_04G0009920[nr] |
| AMEX60DDU001006897 | LOC115088534[nr] |
| AMEX60DDU001040700 | AMEX60DDU001040700 |
| AMEX60DDU001018992 | AMEX60DDU001018992 |
| AMEX60DD041555 | AMEX60DD041555 |
| AMEX60DDU001006251 | AMEX60DDU001006251 |
| AMEX60DDU001000445 | AMEX60DDU001000445 |
| AMEX60DDU001021878 | AMEX60DDU001021878 |
| AMEX60DDU001019587 | LOC115457495[nr]\|NLGN2[hs] |
| AMEX60DDU001022716 | AMEX60DDU001022716 |
| AMEX60DD013665 | AMEX60DD013665 |
| AMEX60DDU001035755 | Y1Q_0016067[nr] |
| AMEX60DDU001033038 | AMEX60DDU001033038 |
| AMEX60DDU001014696 | AMEX60DDU001014696 |
| AMEX60DD006933 | AMEX60DD006933 |
| AMEX60DDU001022842 | RIMBP2 |
| AMEX60DD019626 | AMEX60DD019626 |
| AMEX60DD040848 | RPS13 |
| AMEX60DD031970 | AMEX60DD031970 |
| AMEX60DDU001004344 | AMEX60DDU001004344 |
| AMEX60DDU001015545 | AMEX60DDU001015545 |
| AMEX60DD000059 | ZNF300[nr]\|ZNF268[hs] |
| AMEX60DDU001006776 | AMEX60DDU001006776 |
| AMEX60DDU001016973 | AMEX60DDU001016973 |
| AMEX60DDU001034156 | AMEX60DDU001034156 |

| | |
|---|---|
| AMEX60DDU001012538 | AMEX60DDU001012538 |
| AMEX60DD043896 | AFF1 |
| AMEX60DD022383 | PPP1R9A |
| AMEX60DDU001031647 | LOC102367500[nr] |
| AMEX60DDU001031903 | AMEX60DDU001031903 |
| AMEX60DD007589 | DCN |
| AMEX60DD001102 | LOC112944919[nr] |
| AMEX60DD006099 | AMEX60DD006099 |
| AMEX60DD008305 | AMEX60DD008305 |
| AMEX60DD053540 | AMEX60DD053540 |
| AMEX60DD021822 | DR999_PMT04780[nr]\|MTPAP[hs] |
| AMEX60DDU001015755 | AMEX60DDU001015755 |
| AMEX60DD019375 | AMEX60DD019375 |
| AMEX60DD042662 | PST[nr]\|ST8SIA4[hs] |
| AMEX60DDU001038733 | AMEX60DDU001038733 |
| AMEX60DDU001033811 | AMEX60DDU001033811 |
| AMEX60DD017569 | AMEX60DD017569 |
| AMEX60DDU001007831 | LOC104942223[nr] |
| AMEX60DD056422 | LOC115093345[nr]\|GJC1[hs] |
| AMEX60DDU001011168 | AMEX60DDU001011168 |
| AMEX60DDU001028417 | AMEX60DDU001028417 |
| AMEX60DD037236 | UPF3B |
| AMEX60DDU001016434 | AMEX60DDU001016434 |
| AMEX60DD055354 | AMEX60DD055354 |
| AMEX60DDU001017524 | DNTS_032827[nr] |
| AMEX60DDU001004205 | AMEX60DDU001004205 |
| AMEX60DD051587 | AMEX60DD051587 |
| AMEX60DD019303 | DIRAS3[nr]\|DIRAS2[hs] |
| AMEX60DDU001008386 | CEP83 |
| AMEX60DDU001006289 | LOC108698892[nr] |
| AMEX60DDU001019184 | AMEX60DDU001019184 |
| AMEX60DDU001014271 | AMEX60DDU001014271 |
| AMEX60DDU001026376 | AMEX60DDU001026376 |
| AMEX60DD006091 | D4764_0014460[nr] |
| AMEX60DD035252 | LOC115465046[nr]\|CYP1B1[hs] |
| AMEX60DD054451 | YWHAG[nr] |
| AMEX60DDU001003304 | AMEX60DDU001003304 |
| AMEX60DD035710 | CRLS1 |
| AMEX60DDU001017573 | AMEX60DDU001017573 |
| AMEX60DDU001001346 | LOC102461666[nr] |
| AMEX60DD023681 | LOC116219103[nr] |
| AMEX60DD045594 | AMEX60DD045594 |
| AMEX60DD032480 | LOC108803380[nr]\|ZNF568[hs] |
| AMEX60DDU001032512 | AMEX60DDU001032512 |
| AMEX60DD055601 | AMEX60DD055601 |

| | |
|---|---|
| AMEX60DD042376 | POLK |
| AMEX60DD051396 | DR999_PMT02824[nr]\|CEP104[hs] |
| AMEX60DDU001040803 | AMEX60DDU001040803 |
| AMEX60DD036550 | AMEX60DD036550 |
| AMEX60DD016812 | AMEX60DD016812 |
| AMEX60DDU001034668 | AMEX60DDU001034668 |
| AMEX60DDU001014006 | AMEX60DDU001014006 |
| AMEX60DDU001001016 | ALKBH3 |
| AMEX60DD045286 | AMEX60DD045286 |
| AMEX60DDU001000896 | AMEX60DDU001000896 |
| AMEX60DD044552 | AMEX60DD044552 |
| AMEX60DDU001042074 | AMEX60DDU001042074 |
| AMEX60DDU001009098 | AMEX60DDU001009098 |
| AMEX60DD012348 | LOC114789697[nr]\|ZNF658[hs] |
| AMEX60DD034508 | AMEX60DD034508 |
| AMEX60DDU001019502 | PIH1D1[nr] |
| AMEX60DD010488 | N/A |
| AMEX60DDU001017332 | AMEX60DDU001017332 |
| AMEX60DDU001042178 | AMEX60DDU001042178 |
| AMEX60DDU001029713 | GSTENG00009363001[nr]\|POL[hs] |
| AMEX60DD039617 | AMEX60DD039617 |
| AMEX60DDU001012798 | AMEX60DDU001012798 |
| AMEX60DDU001025232 | AMEX60DDU001025232 |
| AMEX60DD015093 | AMEX60DD015093 |
| AMEX60DDU001041639 | AMEX60DDU001041639 |
| AMEX60DDU001033389 | LOC102461666[nr] |
| AMEX60DDU001040399 | AMEX60DDU001040399 |
| AMEX60DD010826 | RXRB[nr] |
| AMEX60DDU001009840 | AMEX60DDU001009840 |
| AMEX60DD050346 | CIB84_004910[nr]\|TOR1B[hs] |
| AMEX60DDU001023494 | LOC102210904[nr] |
| AMEX60DDU001035866 | D9C73_028124[nr] |
| AMEX60DDU001004996 | L1TD1-LIKE[nr] |
| AMEX60DD023443 | CHST13[nr]\|CHST11[hs] |
| AMEX60DD025394 | INTS5 |
| AMEX60DD008115 | GDI2 |
| AMEX60DDU001005600 | AMEX60DDU001005600 |
| AMEX60DD008367 | GLT8D2 |
| AMEX60DDU001004499 | AMEX60DDU001004499 |
| AMEX60DDU001016357 | LOC112545658[nr] |
| AMEX60DD007762 | LOC106549225[nr] |
| AMEX60DD019775 | LOC102931801[nr] |
| AMEX60DD029254 | AMEX60DD029254 |
| AMEX60DD024581 | LOC102351016[nr]\|TTC9B[hs] |
| AMEX60DD004563 | AMEX60DD004563 |

| | |
| --- | --- |
| AMEX60DDU001030059 | AMEX60DDU001030059 |
| AMEX60DDU001021677 | AMEX60DDU001021677 |
| AMEX60DDU001013039 | AMEX60DDU001013039 |
| AMEX60DD021018 | AMEX60DD021018 |
| AMEX60DD031040 | COIL |
| AMEX60DD011085 | DR999_PMT00486[nr]\|TRMT61A[hs] |
| AMEX60DDU001038694 | AMEX60DDU001038694 |
| AMEX60DDU001015898 | LOC112844208[nr] |
| AMEX60DDU001003896 | LOC108697669[nr] |
| AMEX60DD020913 | AMEX60DD020913 |
| AMEX60DD052866 | AMEX60DD052866 |
| AMEX60DDU001003887 | AMEX60DDU001003887 |
| AMEX60DDU001030967 | AMEX60DDU001030967 |
| AMEX60DDU001025642 | GSONMT00049788001[nr]\|RTL1[hs] |
| AMEX60DD026001 | LOC115076132[nr]\|KCNJ12[hs] |
| AMEX60DD008542 | AMEX60DD008542 |
| AMEX60DD020231 | AMEX60DD020231 |
| AMEX60DD021880 | AMEX60DD021880 |
| AMEX60DD002749 | AMEX60DD002749 |
| AMEX60DD021418 | RHEB |
| AMEX60DDU001029164 | AMEX60DDU001029164 |
| AMEX60DD003102 | LOC115478596[nr]\|PTPRH[hs] |
| AMEX60DD004697 | ABCC8 |
| AMEX60DD009443 | AMEX60DD009443 |
| AMEX60DDU001024564 | AMEX60DDU001024564 |
| AMEX60DDU001031227 | AMEX60DDU001031227 |
| AMEX60DD018276 | LOC112543511[nr] |
| AMEX60DDU001029288 | AMEX60DDU001029288 |
| AMEX60DDU001041286 | XELAEV_18041766MG[nr] |
| AMEX60DD052877 | HPS6 |
| AMEX60DDU001018731 | LOC109072652[nr] |
| AMEX60DD029267 | SUN2 |
| AMEX60DDU001030708 | ORF2P[nr] |
| AMEX60DDU001004367 | AMEX60DDU001004367 |
| AMEX60DDU001021160 | AMEX60DDU001021160 |
| AMEX60DD041848 | AMEX60DD041848 |
| AMEX60DDU001028852 | LOC112154824[nr] |
| AMEX60DDU001029252 | AMEX60DDU001029252 |
| AMEX60DD011033 | AMEX60DD011033 |
| AMEX60DD016965 | AMEX60DD016965 |
| AMEX60DD012818 | TFR2 |
| AMEX60DD024594 | LOC114595149[nr] |
| AMEX60DDU001040611 | AMEX60DDU001040611 |
| AMEX60DDU001035187 | AMEX60DDU001035187 |
| AMEX60DDU001020481 | AMEX60DDU001020481 |

| | |
| --- | --- |
| AMEX60DDU001028341 | AMEX60DDU001028341 |
| AMEX60DDU001035073 | AMEX60DDU001035073 |
| AMEX60DDU001033003 | AMEX60DDU001033003 |
| AMEX60DDU001027850 | AMEX60DDU001027850 |
| AMEX60DDU001012952 | AMEX60DDU001012952 |
| AMEX60DDU001022567 | ROHU_007132[nr] |
| AMEX60DD036820 | AMEX60DD036820 |
| AMEX60DD044011 | ABCG2 |
| AMEX60DDU001016826 | AMEX60DDU001016826 |
| AMEX60DDU001014849 | D9C73_027807[nr]\|RTL1[hs] |
| AMEX60DDU001036662 | LOC102367500[nr] |
| AMEX60DD006411 | INTS13 |
| AMEX60DDU001012633 | AMEX60DDU001012633 |
| AMEX60DDU001005808 | AMEX60DDU001005808 |
| AMEX60DD007452 | LOC101952485[nr]\|SYPL1[hs] |
| AMEX60DD036161 | DUSP10 |
| AMEX60DDU001034694 | ROHU_019343[nr] |
| AMEX60DDU001001122 | AMEX60DDU001001122 |
| AMEX60DDU001026439 | AMEX60DDU001026439 |
| AMEX60DDU001009828 | AMEX60DDU001009828 |
| AMEX60DD052704 | LOC104030140[nr]\|JAKMIP3[hs] |
| AMEX60DD040171 | RPL30 |
| AMEX60DD026289 | LOC115395558[nr]\|LOC340211[hs] |
| AMEX60DDU001017103 | AMEX60DDU001017103 |
| AMEX60DDU001001078 | AMEX60DDU001001078 |
| AMEX60DDU001041483 | LOC114162038[nr] |
| AMEX60DDU001020056 | AMEX60DDU001020056 |
| AMEX60DDU001029046 | LOC115374818[nr] |
| AMEX60DDU001019652 | AMEX60DDU001019652 |
| AMEX60DD026769 | LPCAT3 |
| AMEX60DDU001003816 | AMEX60DDU001003816 |
| AMEX60DDU001030203 | AMEX60DDU001030203 |
| AMEX60DDU001039863 | LOC115088534[nr]\|HARBI1[hs] |
| AMEX60DDU001027417 | AMEX60DDU001027417 |
| AMEX60DDU001017347 | AMEX60DDU001017347 |
| AMEX60DD042830 | AMEX60DD042830 |
| AMEX60DD049344 | AMEX60DD049344 |
| AMEX60DD025959 | AMEX60DD025959 |
| AMEX60DDU001013613 | AMEX60DDU001013613 |
| AMEX60DDU001014419 | AMEX60DDU001014419 |
| AMEX60DDU001006498 | LOC115088534[nr]\|HARBI1[hs] |
| AMEX60DD011545 | SRP14 |
| AMEX60DD031844 | LOC115466075[nr]\|C3P1[hs] |
| AMEX60DD035893 | LOC115086921[nr]\|STON1[hs] |
| AMEX60DD054624 | BCAS3 |

| | |
|---|---|
| AMEX60DD025077 | AMEX60DD025077 |
| AMEX60DD000628 | PSMD9 |
| AMEX60DD000567 | AMEX60DD000567 |
| AMEX60DDU001041925 | AMEX60DDU001041925 |
| AMEX60DDU001017147 | AMEX60DDU001017147 |
| AMEX60DDU001009236 | AMEX60DDU001009236 |
| AMEX60DD030628 | AMEX60DD030628 |
| AMEX60DDU001026928 | AMEX60DDU001026928 |
| AMEX60DD014896 | CKS1B |
| AMEX60DD016240 | AMEX60DD016240 |
| AMEX60DDU001038718 | AMEX60DDU001038718 |
| AMEX60DD041516 | LOC108797454[nr]\|MTARC1[hs] |
| AMEX60DD056028 | MARCO |
| AMEX60DD014444 | MKNK2 |
| AMEX60DD048799 | POU4F1 |
| AMEX60DDU001012567 | LOC115472519[nr] |
| AMEX60DDU001033594 | AMEX60DDU001033594 |
| AMEX60DDU001042062 | AMEX60DDU001042062 |
| AMEX60DDU001028899 | LOC115247863[nr] |
| AMEX60DDU001038077 | AMEX60DDU001038077 |
| AMEX60DD023655 | RFT1 |
| AMEX60DD016492 | AMEX60DD016492 |
| AMEX60DDU001020168 | AMEX60DDU001020168 |
| AMEX60DDU001010728 | AMEX60DDU001010728 |
| AMEX60DDU001039606 | AMEX60DDU001039606 |
| AMEX60DDU001017302 | AMEX60DDU001017302 |
| AMEX60DD022386 | PPP1R9A |
| AMEX60DD004839 | ARNTL |
| AMEX60DDU001008121 | D9C73_028124[nr] |
| AMEX60DD049354 | EEF1AKMT1 |
| AMEX60DD029717 | AMEX60DD029717 |
| AMEX60DDU001009511 | AMEX60DDU001009511 |
| AMEX60DD017050 | TCF25 |
| AMEX60DD010354 | LOC115466361[nr]\|GABBR1[hs] |
| AMEX60DDU001002097 | AMEX60DDU001002097 |
| AMEX60DDU001022637 | AMEX60DDU001022637 |
| AMEX60DDU001034857 | AMEX60DDU001034857 |
| AMEX60DDU001013768 | AMEX60DDU001013768 |
| AMEX60DD000191 | AMEX60DD000191 |
| AMEX60DD020470 | XYLT1 |
| AMEX60DDU001021187 | LOC112545447[nr] |
| AMEX60DDU001040108 | LOC115053042[nr] |
| AMEX60DDU001020358 | AMEX60DDU001020358 |
| AMEX60DDU001016491 | AMEX60DDU001016491 |
| AMEX60DDU001036000 | AMEX60DDU001036000 |

| | |
|---|---|
| AMEX60DD022201 | PTTG1IP[hs] |
| AMEX60DDU001017453 | AMEX60DDU001017453 |
| AMEX60DDU001020940 | AMEX60DDU001020940 |
| AMEX60DDU001010481 | AMEX60DDU001010481 |
| AMEX60DDU001010021 | AMEX60DDU001010021 |
| AMEX60DDU001022577 | SPECC1[nr] |
| AMEX60DDU001026896 | AMEX60DDU001026896 |
| AMEX60DD034668 | LOC115464729[nr]\|ZSCAN2[hs] |
| AMEX60DD048352 | LOC115094349[nr] |
| AMEX60DD049114 | INTS6 |
| AMEX60DDU001017373 | AMEX60DDU001017373 |
| AMEX60DD011124 | AMEX60DD011124 |
| AMEX60DDU001026509 | AMEX60DDU001026509 |
| AMEX60DDU001017543 | LOC112547415[nr] |
| AMEX60DDU001003659 | AMEX60DDU001003659 |
| AMEX60DDU001018280 | AMEX60DDU001018280 |
| AMEX60DD053261 | SFXN4 |
| AMEX60DD034956 | ZFYVE19 |
| AMEX60DDU001036695 | DPX16_12726[nr] |
| AMEX60DDU001032917 | AMEX60DDU001032917 |
| AMEX60DDU001018671 | AMEX60DDU001018671 |
| AMEX60DDU001024360 | LOC112547415[nr] |
| AMEX60DD000937 | GAL3ST1 |
| AMEX60DD056314 | NHEJ1 |
| AMEX60DD006948 | AMEX60DD006948 |
| AMEX60DD010259 | AMEX60DD010259 |
| AMEX60DDU001020618 | RTL1[hs] |
| AMEX60DDU001019133 | AMEX60DDU001019133 |
| AMEX60DDU001035244 | AMEX60DDU001035244 |
| AMEX60DDU001020448 | AMEX60DDU001020448 |
| AMEX60DDU001009563 | AMEX60DDU001009563 |
| AMEX60DDU001005624 | AMEX60DDU001005624 |
| AMEX60DDU001003647 | HNRNPA1[nr] |
| AMEX60DDU001003968 | AMEX60DDU001003968 |
| AMEX60DD018896 | AMEX60DD018896 |
| AMEX60DD006111 | AMEX60DD006111 |
| AMEX60DD043907 | AMEX60DD043907 |
| AMEX60DDU001041476 | AMEX60DDU001041476 |
| AMEX60DDU001026902 | AMEX60DDU001026902 |
| AMEX60DDU001004507 | AMEX60DDU001004507 |
| AMEX60DD012551 | AMEX60DD012551 |
| AMEX60DD025995 | LOC106732794[nr] |
| AMEX60DDU001000401 | AMEX60DDU001000401 |
| AMEX60DD003321 | ARPIN |
| AMEX60DD021270 | AMEX60DD021270 |

| | |
|---|---|
| AMEX60DDU001004894 | AMEX60DDU001004894 |
| AMEX60DDU001022987 | AMEX60DDU001022987 |
| AMEX60DD012737 | ROHU_001855[nr] |
| AMEX60DDU001003650 | AMEX60DDU001003650 |
| AMEX60DDU001012599 | ARMT1[nr] |
| AMEX60DD043394 | CNTLN |
| AMEX60DDU001041241 | AMEX60DDU001041241 |
| AMEX60DDU001003100 | LOC102461666[nr] |
| AMEX60DDU001008352 | AMEX60DDU001008352 |
| AMEX60DDU001017519 | AMEX60DDU001017519 |
| AMEX60DD001645 | HOMER1 |
| AMEX60DDU001004312 | AMEX60DDU001004312 |
| AMEX60DD005739 | ROHU_007132[nr] |
| AMEX60DDU001005536 | AMEX60DDU001005536 |
| AMEX60DDU001040497 | AMEX60DDU001040497 |
| AMEX60DDU001024729 | LOC102447707[nr] |
| AMEX60DDU001023833 | AMEX60DDU001023833 |
| AMEX60DD041381 | LOC102548151[nr] |
| AMEX60DD049311 | AMEX60DD049311 |
| AMEX60DD015283 | AMEX60DD015283 |
| AMEX60DDU001041509 | AMEX60DDU001041509 |
| AMEX60DDU001010385 | AMEX60DDU001010385 |
| AMEX60DD000672 | HVCN1.S[nr]\|HVCN1[hs] |
| AMEX60DDU001037678 | CACNG5 |
| AMEX60DDU001007748 | AMEX60DDU001007748 |
| AMEX60DDU001023118 | AMEX60DDU001023118 |
| AMEX60DD051364 | AMEX60DD051364 |
| AMEX60DD022732 | ABHD5.S[nr]\|ABHD5[hs] |
| AMEX60DD056800 | LOC114789697[nr]\|ZNF345[hs] |
| AMEX60DD022697 | RBMS3 |
| AMEX60DD041285 | LOC114668760[nr]\|ZNF449[hs] |
| AMEX60DD001080 | AMEX60DD001080 |
| AMEX60DDU001037805 | LOC115090287[nr] |
| AMEX60DD021235 | LOC104079010[nr]\|INTS1[hs] |
| AMEX60DDU001014094 | AMEX60DDU001014094 |
| AMEX60DD055741 | SCN2A[hs] |
| AMEX60DD033827 | RARS2 |
| AMEX60DD056433 | LOC114799141[nr]\|ZNF569[hs] |
| AMEX60DDU001004749 | AMEX60DDU001004749 |
| AMEX60DD049575 | MED17 |
| AMEX60DD007763 | CPSF6 |
| AMEX60DDU001039166 | AMEX60DDU001039166 |
| AMEX60DD026618 | AMEX60DD026618 |
| AMEX60DDU001022259 | LOC112545447[nr] |
| AMEX60DD021268 | LOC112547415[nr] |

| | |
|---|---|
| AMEX60DDU001034512 | NAG13[hs] |
| AMEX60DDU001035092 | AMEX60DDU001035092 |
| AMEX60DDU001023560 | LOC102558169[nr]\|HGSNAT[hs] |
| AMEX60DD050405 | RAPGEF1 |
| AMEX60DD012367 | LOC114789697[nr]\|PRDM9[hs] |
| AMEX60DDU001041211 | XELAEV_18043786MG[nr] |
| AMEX60DDU001012296 | AMEX60DDU001012296 |
| AMEX60DD032777 | AMEX60DD032777 |
| AMEX60DDU001004825 | AMEX60DDU001004825 |
| AMEX60DDU001015942 | AMEX60DDU001015942 |
| AMEX60DD031765 | EVI5L |
| AMEX60DDU001032248 | AMEX60DDU001032248 |
| AMEX60DD035826 | OST4[nr]\|HCG23722[hs] |
| AMEX60DDU001036268 | N/A |
| AMEX60DD044801 | AMEX60DD044801 |
| AMEX60DDU001001991 | AMEX60DDU001001991 |
| AMEX60DDU001023145 | AMEX60DDU001023145 |
| AMEX60DD021471 | NUBP1 |
| AMEX60DDU001002235 | AMEX60DDU001002235 |
| AMEX60DD048299 | TAGLN3[nr] |
| AMEX60DDU001000340 | VAMP1 |
| AMEX60DD010862 | LOC114595149[nr] |
| AMEX60DDU001024279 | AMEX60DDU001024279 |
| AMEX60DD029359 | PDXP[nr] |
| AMEX60DDU001036570 | AMEX60DDU001036570 |
| AMEX60DDU001029262 | AMEX60DDU001029262 |
| AMEX60DDU001034046 | AMEX60DDU001034046 |
| AMEX60DDU001027662 | L1TD1-LIKE[nr] |
| AMEX60DDU001037932 | XELAEV_18020989MG[nr] |
| AMEX60DDU001021848 | AMEX60DDU001021848 |
| AMEX60DD006102 | KIAA1522 |
| AMEX60DDU001023507 | AMEX60DDU001023507 |
| AMEX60DD008320 | RPL29 |
| AMEX60DDU001028933 | UY3_00081[nr] |
| AMEX60DDU001008600 | LOC102461666[nr] |
| AMEX60DD011508 | AMEX60DD011508 |
| AMEX60DDU001007182 | LOC102461666[nr] |
| AMEX60DDU001012144 | AMEX60DDU001012144 |
| AMEX60DD005944 | D4764_21G0002310[nr] |
| AMEX60DDU001005528 | LOC102747853[nr]\|TUT4[hs] |
| AMEX60DD043220 | AGTPBP1 |
| AMEX60DDU001002355 | LOC102444972[nr] |
| AMEX60DD047875 | RAB20 |
| AMEX60DDU001022991 | AMEX60DDU001022991 |
| AMEX60DDU001008517 | LOC115468278[nr]\|TRIM11[hs] |

| | |
| --- | --- |
| AMEX60DDU001041036 | AMEX60DDU001041036 |
| AMEX60DDU001037512 | AMEX60DDU001037512 |
| AMEX60DDU001001216 | AMEX60DDU001001216 |
| AMEX60DDU001022399 | AMEX60DDU001022399 |
| AMEX60DD030058 | OJAV_G00236990[nr] |
| AMEX60DD006378 | AMEX60DD006378 |
| AMEX60DD044416 | AMEX60DD044416 |
| AMEX60DDU001014951 | AMEX60DDU001014951 |
| AMEX60DDU001001492 | AMEX60DDU001001492 |
| AMEX60DD015978 | APLP1 |
| AMEX60DDU001020964 | AMEX60DDU001020964 |
| AMEX60DDU001041718 | AMEX60DDU001041718 |
| AMEX60DD025021 | AMEX60DD025021 |
| AMEX60DDU001029403 | E1301_TTI023775[nr]\|LOC100130764[hs] |
| AMEX60DD030158 | LOC115476574[nr]\|TRIM62[hs] |
| AMEX60DDU001030154 | AMEX60DDU001030154 |
| AMEX60DDU001004076 | AMEX60DDU001004076 |
| AMEX60DDU001029222 | AMEX60DDU001029222 |
| AMEX60DD029576 | LOC101946585[nr]\|NR1D2[hs] |
| AMEX60DD042076 | AMEX60DD042076 |
| AMEX60DD032017 | CARM1 |
| AMEX60DD007754 | GAS2L3 |
| AMEX60DDU001022786 | LOC115815316[nr] |
| AMEX60DD022630 | AMEX60DD022630 |
| AMEX60DDU001013820 | AMEX60DDU001013820 |
| AMEX60DDU001015752 | AMEX60DDU001015752 |
| AMEX60DD028405 | LOC115474130[nr] |
| AMEX60DDU001015873 | ROHU_010238[nr] |
| AMEX60DD022051 | TPK1 |
| AMEX60DD047264 | ZSWIM2 |
| AMEX60DD043060 | AOPEP |
| AMEX60DDU001022718 | AMEX60DDU001022718 |
| AMEX60DD052455 | ADO |
| AMEX60DDU001038632 | AMEX60DDU001038632 |
| AMEX60DDU001039547 | AMEX60DDU001039547 |
| AMEX60DD050841 | XPO5[nr] |
| AMEX60DD055667 | HAT1[nr] |
| AMEX60DDU001001530 | LOC115083631[nr]\|ZNF182[hs] |
| AMEX60DD006982 | LOC115090552[nr]\|PARP12[hs] |
| AMEX60DD015984 | PROSER3 |
| AMEX60DD012410 | AMEX60DD012410 |
| AMEX60DDU001015900 | AMEX60DDU001015900 |
| AMEX60DD041758 | DR999_PMT09060[nr]\|ELAC1[hs] |
| AMEX60DDU001001944 | AMEX60DDU001001944 |
| AMEX60DD033754 | LOC104403791[nr]\|CEP162[hs] |

| | |
| --- | --- |
| AMEX60DD022584 | TOPBP1 |
| AMEX60DD051669 | ANAPC16 |
| AMEX60DD001214 | LOC113962762[nr]|SNRNP200[hs] |
| AMEX60DDU001025515 | AMEX60DDU001025515 |
| AMEX60DDU001012452 | LOC115576546[nr] |
| AMEX60DD029803 | EIF4B |
| AMEX60DD003060 | RPS12 |
| AMEX60DDU001020042 | LOC102461666[nr] |
| AMEX60DDU001023207 | AMEX60DDU001023207 |
| AMEX60DDU001029063 | LIN1[nr] |
| AMEX60DDU001006723 | AMEX60DDU001006723 |
| AMEX60DDU001026256 | AMEX60DDU001026256 |
| AMEX60DD051561 | AMEX60DD051561 |
| AMEX60DD003981 | AMEX60DD003981 |
| AMEX60DDU001018047 | AMEX60DDU001018047 |
| AMEX60DDU001032887 | LOC108704395[nr] |
| AMEX60DDU001039325 | AMEX60DDU001039325 |
| AMEX60DDU001018527 | AMEX60DDU001018527 |
| AMEX60DDU001029483 | AMEX60DDU001029483 |
| AMEX60DDU001012894 | AMEX60DDU001012894 |
| AMEX60DDU001003379 | AMEX60DDU001003379 |
| AMEX60DDU001027397 | AMEX60DDU001027397 |
| AMEX60DDU001030677 | AMEX60DDU001030677 |
| AMEX60DD048195 | UBAC2 |
| AMEX60DDU001013699 | AMEX60DDU001013699 |
| AMEX60DD027891 | DR999_PMT17304[nr]|LMAN2[hs] |
| AMEX60DD035170 | AMEX60DD035170 |
| AMEX60DDU001038769 | AMEX60DDU001038769 |
| AMEX60DD055516 | LOC116223618[nr] |
| AMEX60DD055652 | ERICH2[nr] |
| AMEX60DD022709 | STT3B |
| AMEX60DDU001018805 | AMEX60DDU001018805 |
| AMEX60DDU001037831 | AMEX60DDU001037831 |
| AMEX60DDU001020096 | AMEX60DDU001020096 |
| AMEX60DDU001007155 | GUK1 |
| AMEX60DD040792 | ROHU_031334[nr] |
| AMEX60DDU001016815 | LOC112544220[nr] |
| AMEX60DD022145 | AMEX60DD022145 |
| AMEX60DD029615 | EEF1AKMT3[nr] |
| AMEX60DDU001008543 | LOC115090287[nr] |
| AMEX60DDU001003222 | LOC107375903[nr] |
| AMEX60DDU001021856 | AMEX60DDU001021856 |
| AMEX60DD030418 | RANBP17 |
| AMEX60DD013292 | AMEX60DD013292 |
| AMEX60DD025011 | CYT[nr] |

| | |
|---|---|
| AMEX60DD044337 | FOCAD |
| AMEX60DD055772 | LOC104637444[nr]|KCNH7[hs] |
| AMEX60DD033793 | AMEX60DD033793 |
| AMEX60DDU001009689 | AMEX60DDU001009689 |
| AMEX60DD039176 | UBXN2B[hs] |
| AMEX60DD042446 | MAP1B |
| AMEX60DD032079 | AMEX60DD032079 |
| AMEX60DDU001007922 | AMEX60DDU001007922 |
| AMEX60DD052746 | AMEX60DD052746 |
| AMEX60DD017725 | AMEX60DD017725 |
| AMEX60DDU001025269 | LOC112545447[nr] |
| AMEX60DDU001016571 | AMEX60DDU001016571 |
| AMEX60DDU001038697 | AMEX60DDU001038697 |
| AMEX60DD008331 | RPAP3 |
| AMEX60DD051920 | LOC106511181[nr] |
| AMEX60DDU001001858 | AMEX60DDU001001858 |
| AMEX60DDU001025548 | AMEX60DDU001025548 |
| AMEX60DDU001027150 | AMEX60DDU001027150 |
| AMEX60DDU001011865 | AMEX60DDU001011865 |
| AMEX60DDU001018248 | AMEX60DDU001018248 |
| AMEX60DDU001034333 | PWP1 |
| AMEX60DD023656 | AMEX60DD023656 |
| AMEX60DDU001030946 | AMEX60DDU001030946 |
| AMEX60DD038271 | AMEX60DD038271 |
| AMEX60DDU001028303 | AMEX60DDU001028303 |
| AMEX60DDU001005435 | PARPI_0017348[nr] |
| AMEX60DDU001018713 | AMEX60DDU001018713 |
| AMEX60DDU001003803 | LOC106732794[nr] |
| AMEX60DD017004 | WWP2 |
| AMEX60DD052479 | ANK3 |
| AMEX60DD024520 | AMEX60DD024520 |
| AMEX60DD027756 | AMEX60DD027756 |
| AMEX60DD032930 | ENPP4 |
| AMEX60DD017262 | AMEX60DD017262 |
| AMEX60DD019468 | AMEX60DD019468 |
| AMEX60DD023712 | AMEX60DD023712 |
| AMEX60DD031593 | AMEX60DD031593 |
| AMEX60DD027806 | AMEX60DD027806 |
| AMEX60DD042866 | SNX24 |
| AMEX60DD024686 | AMEX60DD024686 |
| AMEX60DD045542 | PDGFRA |
| AMEX60DD043601 | LOC115080644[nr] |
| AMEX60DD000404 | CABIN1 |
| AMEX60DDU001008374 | AMEX60DDU001008374 |
| AMEX60DDU001010847 | LOC112543511[nr] |

| | |
| --- | --- |
| AMEX60DD054667 | AMEX60DD054667 |
| AMEX60DD001477 | CAPN10[nr] |
| AMEX60DD031846 | LOC115080148[nr]\|C3P1[hs] |
| AMEX60DDU001019880 | AMEX60DDU001019880 |
| AMEX60DD046848 | AMEX60DD046848 |
| AMEX60DD040971 | PRDM9 |
| AMEX60DDU001022849 | AMEX60DDU001022849 |
| AMEX60DD055592 | AGPS[hs] |
| AMEX60DD031645 | AMEX60DD031645 |
| AMEX60DD039851 | PPP1R42[nr] |
| AMEX60DDU001018230 | AMEX60DDU001018230 |
| AMEX60DDU001036189 | EBF4[nr]\|EBF3[hs] |
| AMEX60DDU001035224 | AMEX60DDU001035224 |
| AMEX60DD021128 | LOC115463458[nr]\|MON1B[hs] |
| AMEX60DD042364 | AMEX60DD042364 |
| AMEX60DDU001025690 | AMEX60DDU001025690 |
| AMEX60DDU001018645 | AMEX60DDU001018645 |
| AMEX60DD053732 | EOD39_22133[nr] |
| AMEX60DD010552 | LOC115080387[nr] |
| AMEX60DDU001042070 | AMEX60DDU001042070 |
| AMEX60DDU001030856 | LOC106731944[nr] |
| AMEX60DDU001003453 | AMEX60DDU001003453 |
| AMEX60DDU001023390 | AMEX60DDU001023390 |
| AMEX60DD035321 | LOC115094273[nr] |
| AMEX60DDU001001172 | LOC115418094[nr]\|ERVW-1[hs] |
| AMEX60DD039463 | AMEX60DD039463 |
| AMEX60DD027292 | VAPB |
| AMEX60DD006629 | LOC112238861[nr]\|CWF19L1[hs] |
| AMEX60DD010720 | MSH5 |
| AMEX60DD004313 | KCNQ1 |
| AMEX60DD053225 | FAM204A |
| AMEX60DDU001006432 | AMEX60DDU001006432 |
| AMEX60DD054935 | TLCD2.S[nr]\|TLCD2[hs] |
| AMEX60DD039850 | AMEX60DD039850 |
| AMEX60DD044943 | LOC115388170[nr] |
| AMEX60DD053260 | LOC106635197[nr]\|DENND10[hs] |
| AMEX60DDU001035566 | LOC115395558[nr] |
| AMEX60DDU001019241 | WDR3[nr] |
| AMEX60DDU001001505 | AMEX60DDU001001505 |
| AMEX60DD031505 | GPS1 |
| AMEX60DDU001025502 | AMEX60DDU001025502 |
| AMEX60DD025254 | AMEX60DD025254 |
| AMEX60DDU001028412 | MBIP |
| AMEX60DD012791 | AMEX60DD012791 |
| AMEX60DD036379 | AMEX60DD036379 |

| | |
|---|---|
| AMEX60DDU001010534 | AMEX60DDU001010534 |
| AMEX60DD007013 | AMEX60DD007013 |
| AMEX60DDU001024451 | AMEX60DDU001024451 |
| AMEX60DD050879 | UAP1L1 |
| AMEX60DD040814 | AMEX60DD040814 |
| AMEX60DD015867 | ETFB |
| AMEX60DD055572 | PLEKHA3[nr] |
| AMEX60DDU001005740 | AMEX60DDU001005740 |
| AMEX60DDU001037412 | AMEX60DDU001037412 |
| AMEX60DDU001030527 | XELAEV_18022768MG[nr] |
| AMEX60DDU001040228 | AMEX60DDU001040228 |
| AMEX60DDU001035935 | AMEX60DDU001035935 |
| AMEX60DDU001041142 | AMEX60DDU001041142 |
| AMEX60DDU001025657 | E1301_TTI005140[nr] |
| AMEX60DDU001023574 | PEG10[hs] |
| AMEX60DDU001038304 | AMEX60DDU001038304 |
| AMEX60DDU001000294 | DPX16_9931[nr] |
| AMEX60DDU001001011 | LOC114162038[nr] |
| AMEX60DD007182 | H1-3[hs] |
| AMEX60DD033927 | AMEX60DD033927 |
| AMEX60DDU001025088 | GSONMT00045911001[nr]\|NAG13[hs] |
| AMEX60DDU001031588 | AMEX60DDU001031588 |
| AMEX60DD023856 | ASPDH[nr] |
| AMEX60DD053454 | CHEK1[nr] |
| AMEX60DD008348 | AMEX60DD008348 |
| AMEX60DD006978 | AMEX60DD006978 |
| AMEX60DDU001013136 | AMEX60DDU001013136 |
| AMEX60DDU001020573 | LOC102461666[nr] |
| AMEX60DDU001019116 | AMEX60DDU001019116 |
| AMEX60DD027447 | AMEX60DD027447 |
| AMEX60DD017894 | AMEX60DD017894 |
| AMEX60DD007933 | AMEX60DD007933 |
| AMEX60DD040394 | ENPP2[nr] |
| AMEX60DDU001017693 | ABRAXAS2[nr] |
| AMEX60DD031402 | AMEX60DD031402 |
| AMEX60DD012870 | AMEX60DD012870 |
| AMEX60DD015601 | ATP6V0D1.L[nr]\|ATP6V0D1[hs] |
| AMEX60DDU001018641 | AMEX60DDU001018641 |
| AMEX60DD006867 | RESF1 |
| AMEX60DD015621 | AMEX60DD015621 |
| AMEX60DDU001031600 | AMEX60DDU001031600 |
| AMEX60DD029879 | AMEX60DD029879 |
| AMEX60DDU001004937 | AMEX60DDU001004937 |
| AMEX60DDU001000494 | AMEX60DDU001000494 |
| AMEX60DD001231 | AMEX60DD001231 |

| | |
|---|---|
| AMEX60DDU001005790 | AMEX60DDU001005790 |
| AMEX60DDU001038578 | LOC115567150[nr] |
| AMEX60DDU001001668 | AMEX60DDU001001668 |
| AMEX60DDU001013717 | AMEX60DDU001013717 |
| AMEX60DDU001023581 | AMEX60DDU001023581 |
| AMEX60DDU001027618 | AMEX60DDU001027618 |
| AMEX60DDU001017184 | AMEX60DDU001017184 |
| AMEX60DDU001041083 | LOC106702273[nr]\|ENV[hs] |
| AMEX60DDU001028569 | AMEX60DDU001028569 |
| AMEX60DD021006 | LOC109292125[nr] |
| AMEX60DD047330 | SYNJ1 |
| AMEX60DD025483 | LOC108713979[nr]\|LOC105373926[hs] |
| AMEX60DDU001019186 | AMEX60DDU001019186 |
| AMEX60DDU001039101 | AMEX60DDU001039101 |
| AMEX60DD015414 | H355_000179[nr]\|CPNE2[hs] |
| AMEX60DDU001013418 | LOC108702355[nr]\|TRIM69[hs] |
| AMEX60DDU001034127 | AMEX60DDU001034127 |
| AMEX60DDU001006384 | AMEX60DDU001006384 |
| AMEX60DD007048 | AMEX60DD007048 |
| AMEX60DDU001009556 | AMEX60DDU001009556 |
| AMEX60DD038281 | DR999_PMT07893[nr]\|PPP1R3G[hs] |
| AMEX60DDU001006454 | AMEX60DDU001006454 |
| AMEX60DDU001027875 | AMEX60DDU001027875 |
| AMEX60DDU001009315 | AMEX60DDU001009315 |
| AMEX60DD035416 | FANCL |
| AMEX60DDU001014237 | LOC112547415[nr] |
| AMEX60DD039587 | AMEX60DD039587 |
| AMEX60DDU001005909 | AMEX60DDU001005909 |
| AMEX60DD025391 | AMEX60DD025391 |
| AMEX60DDU001009019 | AMEX60DDU001009019 |
| AMEX60DDU001028177 | AMEX60DDU001028177 |
| AMEX60DDU001004458 | AMEX60DDU001004458 |
| AMEX60DD035672 | AMEX60DD035672 |
| AMEX60DDU001004839 | AMEX60DDU001004839 |
| AMEX60DD036490 | AMEX60DD036490 |
| AMEX60DDU001009470 | LOC103064845[nr]\|CAMK1D[hs] |
| AMEX60DDU001007884 | AMEX60DDU001007884 |
| AMEX60DDU001009513 | UPF2 |
| AMEX60DDU001019236 | AMEX60DDU001019236 |
| AMEX60DD031995 | ZNF653 |
| AMEX60DDU001018546 | AMEX60DDU001018546 |
| AMEX60DD026535 | LOC115458425[nr]\|RAP1GAP[hs] |
| AMEX60DDU001031633 | AMEX60DDU001031633 |
| AMEX60DD047802 | INPP4A |
| AMEX60DDU001030752 | AMEX60DDU001030752 |

| | |
|---|---|
| AMEX60DDU001008472 | LOC112543511[nr] |
| AMEX60DDU001036656 | AMEX60DDU001036656 |
| AMEX60DDU001001661 | LOC113105364[nr] |
| AMEX60DDU001002697 | LOC115090287[nr] |
| AMEX60DDU001010704 | AMEX60DDU001010704 |
| AMEX60DDU001041907 | AMEX60DDU001041907 |
| AMEX60DDU001042011 | POL[nr]\|HCG_1642748[hs] |
| AMEX60DD025846 | IGSF6 |
| AMEX60DDU001005659 | LOC113014514[nr] |
| AMEX60DD041166 | LOC115086019[nr]\|GIMAP4[hs] |
| AMEX60DD046538 | AMEX60DD046538 |
| AMEX60DD014187 | AMEX60DD014187 |
| AMEX60DD017111 | AMEX60DD017111 |
| AMEX60DD017341 | AMEX60DD017341 |
| AMEX60DD019994 | AMEX60DD019994 |
| AMEX60DD050532 | GOLGA1 |
| AMEX60DD007835 | XELAEV_18000510MG[nr] |
| AMEX60DD041211 | PRDM9 |
| AMEX60DDU001000909 | AMEX60DDU001000909 |
| AMEX60DD037012 | MSN |
| AMEX60DD024105 | LOC115090433[nr]\|CYB561D2[hs] |
| AMEX60DDU001032378 | LOC110073471[nr] |
| AMEX60DD052107 | LOC115076781[nr]\|CRIM1[hs] |
| AMEX60DDU001022162 | AMEX60DDU001022162 |
| AMEX60DD021416 | AMEX60DD021416 |
| AMEX60DD022691 | AMEX60DD022691 |
| AMEX60DD045685 | LOC100027227[nr]\|PGM2[hs] |
| AMEX60DDU001010884 | AMEX60DDU001010884 |
| AMEX60DD054210 | AMEX60DD054210 |
| AMEX60DD055763 | LOC107385082[nr] |
| AMEX60DDU001017071 | AMEX60DDU001017071 |
| AMEX60DDU001033724 | AMEX60DDU001033724 |
| AMEX60DDU001029857 | AMEX60DDU001029857 |
| AMEX60DDU001001104 | AMEX60DDU001001104 |
| AMEX60DD018308 | ARHGAP29 |
| AMEX60DD032146 | RFX1 |
| AMEX60DDU001028212 | AMEX60DDU001028212 |
| AMEX60DDU001041702 | AMEX60DDU001041702 |
| AMEX60DDU001018561 | GAN |
| AMEX60DD005415 | AMEX60DD005415 |
| AMEX60DDU001041458 | AMEX60DDU001041458 |
| AMEX60DDU001023903 | AMEX60DDU001023903 |
| AMEX60DDU001013682 | AMEX60DDU001013682 |
| AMEX60DD006843 | AMEX60DD006843 |
| AMEX60DDU001002149 | DHX36.S[nr] |

| | |
| --- | --- |
| AMEX60DDU001016757 | AMEX60DDU001016757 |
| AMEX60DD029996 | LLAP_22277[nr]\|FMNL3[hs] |
| AMEX60DDU001001838 | AMEX60DDU001001838 |
| AMEX60DDU001023889 | AMEX60DDU001023889 |
| AMEX60DDU001036405 | AMEX60DDU001036405 |
| AMEX60DD037920 | LOC112118705[nr]\|CCR4[hs] |
| AMEX60DD026700 | LOC104152140[nr] |
| AMEX60DD011403 | AMEX60DD011403 |
| AMEX60DDU001031623 | AMEX60DDU001031623 |
| AMEX60DD052252 | CSGALNACT2 |
| AMEX60DD040878 | PRDM9[nr]\|ZNF300[hs] |
| AMEX60DD041646 | PIK3C3[nr] |
| AMEX60DD005814 | AMEX60DD005814 |
| AMEX60DDU001035469 | AMEX60DDU001035469 |
| AMEX60DDU001035188 | LOC106702273[nr]\|ENV[hs] |
| AMEX60DDU001033705 | LOC107583309[nr] |
| AMEX60DDU001032936 | AMEX60DDU001032936 |
| AMEX60DDU001024016 | AMEX60DDU001024016 |
| AMEX60DDU001027448 | AMEX60DDU001027448 |
| AMEX60DD012602 | SPEN[nr] |
| AMEX60DDU001000617 | AMEX60DDU001000617 |
| AMEX60DD032284 | AMEX60DD032284 |
| AMEX60DDU001020904 | AMEX60DDU001020904 |
| AMEX60DD003013 | IQCG |
| AMEX60DD000046 | PARPI_0026559[nr]\|TMEM132B[hs] |
| AMEX60DDU001034795 | AMEX60DDU001034795 |
| AMEX60DDU001027730 | LOC112543511[nr] |
| AMEX60DDU001004292 | LOC108704594[nr] |
| AMEX60DDU001014852 | GPR61 |
| AMEX60DD008524 | KLHL12 |
| AMEX60DDU001004261 | AMEX60DDU001004261 |
| AMEX60DD028014 | AMEX60DD028014 |
| AMEX60DDU001032855 | AMEX60DDU001032855 |
| AMEX60DDU001033278 | VMD2[nr] |
| AMEX60DD044138 | LOC115459114[nr]\|CXCL8[hs] |
| AMEX60DDU001012476 | PARPI_0027357[nr] |
| AMEX60DD001557 | SLC7A14 |
| AMEX60DD046815 | AMEX60DD046815 |
| AMEX60DDU001030909 | AMEX60DDU001030909 |
| AMEX60DDU001037438 | AMEX60DDU001037438 |
| AMEX60DD028727 | LOC115073442[nr] |
| AMEX60DDU001035356 | AMEX60DDU001035356 |
| AMEX60DD020771 | AMEX60DD020771 |
| AMEX60DD033832 | AMEX60DD033832 |
| AMEX60DDU001041237 | AMEX60DDU001041237 |

| | |
| --- | --- |
| AMEX60DD013677 | AMEX60DD013677 |
| AMEX60DDU001005274 | DHX36.S[nr] |
| AMEX60DD030633 | AMEX60DD030633 |
| AMEX60DDU001035055 | LOC104389132[nr]\|CD163[hs] |
| AMEX60DDU001005875 | AMEX60DDU001005875 |
| AMEX60DD043282 | AMEX60DD043282 |
| AMEX60DD010962 | N/A |
| AMEX60DDU001039077 | CTNND1[nr] |
| AMEX60DDU001016982 | LOC102356884[nr] |
| AMEX60DD008793 | FKBP5 |
| AMEX60DDU001010038 | AMEX60DDU001010038 |
| AMEX60DDU001037261 | ORF2P[nr] |
| AMEX60DD046028 | LOC101949915[nr] |
| AMEX60DDU001035510 | AMEX60DDU001035510 |
| AMEX60DDU001026188 | AMEX60DDU001026188 |
| AMEX60DDU001041434 | AMEX60DDU001041434 |
| AMEX60DD042837 | AMEX60DD042837 |
| AMEX60DDU001034335 | RPS24 |
| AMEX60DD053427 | ZNF572[nr]\|ZNF180[hs] |
| AMEX60DD048507 | AMEX60DD048507 |
| AMEX60DD048508 | AMEX60DD048508 |
| AMEX60DDU001016432 | AMEX60DDU001016432 |
| AMEX60DDU001037419 | AMEX60DDU001037419 |
| AMEX60DD051981 | AMEX60DD051981 |
| AMEX60DDU001030906 | XELAEV_18031894MG[nr] |
| AMEX60DDU001040404 | AMEX60DDU001040404 |
| AMEX60DD001630 | AMEX60DD001630 |
| AMEX60DDU001003776 | AMEX60DDU001003776 |
| AMEX60DD053937 | PAFAH1B2 |
| AMEX60DDU001014400 | LOC111947684[nr] |
| AMEX60DDU001017248 | AMEX60DDU001017248 |
| AMEX60DDU001019775 | AMEX60DDU001019775 |
| AMEX60DD042248 | SGTB |
| AMEX60DDU001032972 | AMEX60DDU001032972 |
| AMEX60DDU001011705 | AMEX60DDU001011705 |
| AMEX60DD036418 | VEGFA |
| AMEX60DD019172 | WDR47 |
| AMEX60DDU001000760 | LOC106538964[nr] |
| AMEX60DDU001005256 | LOC115090287[nr] |
| AMEX60DDU001017395 | AMEX60DDU001017395 |
| AMEX60DD017733 | RPGRIP1L |
| AMEX60DDU001041659 | AMEX60DDU001041659 |
| AMEX60DD038214 | AMEX60DD038214 |
| AMEX60DDU001000798 | AMEX60DDU001000798 |
| AMEX60DDU001035379 | LOC102461666[nr] |

| | |
|---|---|
| AMEX60DDU001013096 | AMEX60DDU001013096 |
| AMEX60DDU001008765 | AMEX60DDU001008765 |
| AMEX60DD015152 | BOLA1[nr] |
| AMEX60DD028877 | AMEX60DD028877 |
| AMEX60DDU001029602 | AMEX60DDU001029602 |
| AMEX60DDU001013478 | AMEX60DDU001013478 |
| AMEX60DD016533 | LOC115080241[nr]\|SPAG9[hs] |
| AMEX60DD028068 | LOC115074096[nr]\|ITGAD[hs] |
| AMEX60DDU001034444 | AMEX60DDU001034444 |
| AMEX60DD002953 | GOLGA7 |
| AMEX60DDU001025353 | AMEX60DDU001025353 |
| AMEX60DD042319 | TBCA |
| AMEX60DD046642 | MRPS26 |
| AMEX60DD045258 | MFAP3L |
| AMEX60DDU001023074 | AMEX60DDU001023074 |
| AMEX60DD040028 | CA2 |
| AMEX60DDU001038460 | AMEX60DDU001038460 |
| AMEX60DD019851 | AMEX60DD019851 |
| AMEX60DDU001013745 | AMEX60DDU001013745 |
| AMEX60DDU001035295 | LOC102775618[nr]\|ZNF394[hs] |
| AMEX60DDU001014109 | LOC112547415[nr] |
| AMEX60DDU001030604 | AMEX60DDU001030604 |
| AMEX60DDU001015008 | LOC112844208[nr] |
| AMEX60DDU001013135 | AMEX60DDU001013135 |
| AMEX60DDU001014018 | AMEX60DDU001014018 |
| AMEX60DDU001010441 | DNAH10[nr] |
| AMEX60DD043012 | AMEX60DD043012 |
| AMEX60DDU001020480 | AMEX60DDU001020480 |
| AMEX60DDU001039309 | AMEX60DDU001039309 |
| AMEX60DDU001026466 | AMEX60DDU001026466 |
| AMEX60DD030920 | ATP5PD |
| AMEX60DD019153 | DIPK1A |
| AMEX60DDU001008871 | DUI87_04511[nr]\|ASIC4[hs] |
| AMEX60DD001082 | AMEX60DD001082 |
| AMEX60DD027592 | AMEX60DD027592 |
| AMEX60DDU001008945 | AMEX60DDU001008945 |
| AMEX60DDU001030545 | AMEX60DDU001030545 |
| AMEX60DDU001030986 | AMEX60DDU001030986 |
| AMEX60DDU001023034 | LOC115381268[nr] |
| AMEX60DD019294 | RPE65 |
| AMEX60DDU001028756 | AMEX60DDU001028756 |
| AMEX60DD002710 | AMEX60DD002710 |
| AMEX60DDU001011322 | HNRNPA1[nr] |
| AMEX60DD047530 | VGLL3 |
| AMEX60DDU001018122 | AMEX60DDU001018122 |

| | |
|---|---|
| AMEX60DD044313 | N/A |
| AMEX60DD008288 | AMEX60DD008288 |
| AMEX60DD029399 | LOC115094715[nr]\|ZNF300[hs] |
| AMEX60DD037908 | VOPP1 |
| AMEX60DD009699 | AMEX60DD009699 |
| AMEX60DD046913 | AMEX60DD046913 |
| AMEX60DDU001029496 | LOC114595149[nr] |
| AMEX60DDU001010380 | AMEX60DDU001010380 |
| AMEX60DD019989 | AMEX60DD019989 |
| AMEX60DDU001039145 | LOC102461666[nr] |
| AMEX60DDU001039210 | AMEX60DDU001039210 |
| AMEX60DD047912 | DR999_PMT09309[nr]\|C3ORF38[hs] |
| AMEX60DDU001001496 | AMEX60DDU001001496 |
| AMEX60DD046618 | AMEX60DD046618 |
| AMEX60DDU001018484 | AMEX60DDU001018484 |
| AMEX60DD025550 | BGN |
| AMEX60DDU001020494 | AMEX60DDU001020494 |
| AMEX60DDU001005645 | LOC115053042[nr] |
| AMEX60DDU001007235 | AMEX60DDU001007235 |
| AMEX60DDU001002989 | AMEX60DDU001002989 |
| AMEX60DDU001012057 | LOC111922776[nr] |
| AMEX60DD049940 | LOC102939541[nr]\|ZNF208[hs] |
| AMEX60DD030061 | AMEX60DD030061 |
| AMEX60DDU001037998 | AMEX60DDU001037998 |
| AMEX60DDU001020820 | LOC115777477[nr] |
| AMEX60DDU001032829 | AMEX60DDU001032829 |
| AMEX60DD042874 | AMEX60DD042874 |
| AMEX60DDU001001012 | AMEX60DDU001001012 |
| AMEX60DDU001004144 | AMEX60DDU001004144 |
| AMEX60DDU001035132 | AMEX60DDU001035132 |
| AMEX60DD036577 | LOC115815316[nr] |
| AMEX60DDU001038014 | AMEX60DDU001038014 |
| AMEX60DD047910 | LOC109137026[nr] |
| AMEX60DDU001023237 | LOC112543511[nr] |
| AMEX60DD001284 | AMEX60DD001284 |
| AMEX60DD035491 | AMEX60DD035491 |
| AMEX60DD050636 | AMEX60DD050636 |
| AMEX60DDU001000559 | LOC106703957[nr] |
| AMEX60DDU001000344 | AMEX60DDU001000344 |
| AMEX60DD003322 | ZNF710 |
| AMEX60DD053274 | SEC23IP |
| AMEX60DDU001006946 | AMEX60DDU001006946 |
| AMEX60DDU001023608 | AMEX60DDU001023608 |
| AMEX60DDU001023479 | AMEX60DDU001023479 |
| AMEX60DD050943 | NRARP |

| | |
|---|---|
| AMEX60DD045656 | UBE2K[nr] |
| AMEX60DDU001019252 | LOC102459646[nr] |
| AMEX60DDU001038321 | AMEX60DDU001038321 |
| AMEX60DDU001024616 | AMEX60DDU001024616 |
| AMEX60DD032295 | AMEX60DD032295 |
| AMEX60DD051257 | AMEX60DD051257 |
| AMEX60DDU001032695 | DPX16_3403[nr] |
| AMEX60DD041962 | PRKAA1 |
| AMEX60DDU001023961 | AMEX60DDU001023961 |
| AMEX60DD048202 | AMEX60DD048202 |
| AMEX60DDU001005432 | AMEX60DDU001005432 |
| AMEX60DDU001003734 | AMEX60DDU001003734 |
| AMEX60DDU001002480 | AMEX60DDU001002480 |
| AMEX60DD004286 | FAH |
| AMEX60DD040058 | LOC115460507[nr] |
| AMEX60DD037342 | AMEX60DD037342 |
| AMEX60DDU001025863 | AMEX60DDU001025863 |
| AMEX60DDU001036635 | AMEX60DDU001036635 |
| AMEX60DDU001023682 | AMEX60DDU001023682 |
| AMEX60DD052320 | ALDH4A1 |
| AMEX60DD050795 | AMEX60DD050795 |
| AMEX60DDU001034177 | LOC115088534[nr]\|HARBI1[hs] |
| AMEX60DDU001029393 | AMEX60DDU001029393 |
| AMEX60DDU001032701 | AMEX60DDU001032701 |
| AMEX60DDU001022486 | AMEX60DDU001022486 |
| AMEX60DDU001037421 | AMEX60DDU001037421 |
| AMEX60DD004756 | RPL27A |
| AMEX60DD052137 | TMEM269 |
| AMEX60DDU001023520 | LOC111559200[nr] |
| AMEX60DD045686 | RELL1 |
| AMEX60DDU001027504 | AMEX60DDU001027504 |
| AMEX60DD056416 | RPL37 |
| AMEX60DDU001018715 | AMEX60DDU001018715 |
| AMEX60DDU001011567 | AMEX60DDU001011567 |
| AMEX60DD015038 | SLC39A1 |
| AMEX60DDU001014137 | AMEX60DDU001014137 |
| AMEX60DDU001023362 | L1TD1-LIKE[nr] |
| AMEX60DD023068 | PRDM9 |
| AMEX60DDU001026790 | AMEX60DDU001026790 |
| AMEX60DDU001013775 | AMEX60DDU001013775 |
| AMEX60DD048478 | AMEX60DD048478 |
| AMEX60DD038966 | INO80C |
| AMEX60DD001265 | AMEX60DD001265 |
| AMEX60DD011837 | AMEX60DD011837 |
| AMEX60DD024144 | LOC103165227[nr]\|ZNF436[hs] |

| | |
|---|---|
| AMEX60DDU001015016 | AMEX60DDU001015016 |
| AMEX60DDU001009027 | SCAPER |
| AMEX60DD034282 | AMEX60DD034282 |
| AMEX60DD008019 | AMEX60DD008019 |
| AMEX60DDU001006168 | AMEX60DDU001006168 |
| AMEX60DDU001030085 | AMEX60DDU001030085 |
| AMEX60DDU001009859 | AMEX60DDU001009859 |
| AMEX60DDU001034572 | LOC112545447[nr] |
| AMEX60DDU001029757 | AMEX60DDU001029757 |
| AMEX60DDU001040163 | AMEX60DDU001040163 |
| AMEX60DDU001005728 | LOC106733090[nr] |
| AMEX60DDU001003792 | AMEX60DDU001003792 |
| AMEX60DD023145 | TNNC1 |
| AMEX60DDU001022170 | AMEX60DDU001022170 |
| AMEX60DDU001005841 | AMEX60DDU001005841 |
| AMEX60DD021135 | CCDC115 |
| AMEX60DDU001007452 | AMEX60DDU001007452 |
| AMEX60DDU001032655 | AMEX60DDU001032655 |
| AMEX60DDU001027558 | AMEX60DDU001027558 |
| AMEX60DDU001021989 | AMEX60DDU001021989 |
| AMEX60DD003950 | LOC104563362[nr]\|MAN2C1[hs] |
| AMEX60DD034649 | AMEX60DD034649 |
| AMEX60DDU001039537 | AMEX60DDU001039537 |
| AMEX60DD049523 | CTNNA1 |
| AMEX60DDU001012804 | PARPI_0021813[nr] |
| AMEX60DD015767 | LOC115466293[nr]\|TRIM39[hs] |
| AMEX60DD033635 | AB205_0008420[nr]\|SENP6[hs] |
| AMEX60DDU001012603 | AMEX60DDU001012603 |
| AMEX60DD035325 | LOC115094265[nr]\|FLJ20755[hs] |
| AMEX60DDU001026862 | AMEX60DDU001026862 |
| AMEX60DD001813 | CUNH3ORF80[nr]\|C3ORF80[hs] |
| AMEX60DDU001040480 | SETD5[nr] |
| AMEX60DD020135 | AMEX60DD020135 |
| AMEX60DDU001024788 | AMEX60DDU001024788 |
| AMEX60DDU001013297 | AMEX60DDU001013297 |
| AMEX60DDU001018911 | LOC107983535[nr] |
| AMEX60DDU001029508 | LOC112543511[nr] |
| AMEX60DD047226 | LOC110469075[nr] |
| AMEX60DDU001022402 | AMEX60DDU001022402 |
| AMEX60DDU001038586 | AMEX60DDU001038586 |
| AMEX60DDU001032422 | AMEX60DDU001032422 |
| AMEX60DD017253 | LOC104469002[nr]\|COX4I1[hs] |
| AMEX60DDU001041693 | AMEX60DDU001041693 |
| AMEX60DD021638 | UBE3C |
| AMEX60DDU001035851 | GSONMT00055939001[nr] |

| | |
| --- | --- |
| AMEX60DD053240 | SLC18A2 |
| AMEX60DDU001041676 | AMEX60DDU001041676 |
| AMEX60DDU001036115 | AMEX60DDU001036115 |
| AMEX60DD005281 | ATG13 |
| AMEX60DDU001008966 | DPX16_12833[nr] |
| AMEX60DD023884 | TSEN2 |
| AMEX60DDU001013255 | AMEX60DDU001013255 |
| AMEX60DD027965 | AMEX60DD027965 |
| AMEX60DDU001039999 | AMEX60DDU001039999 |
| AMEX60DD004769 | AMEX60DD004769 |
| AMEX60DD025433 | LOC115095150[nr]\|CERK[hs] |
| AMEX60DD010988 | KCNH5[nr] |
| AMEX60DDU001029146 | AMEX60DDU001029146 |
| AMEX60DD011986 | AMEX60DD011986 |
| AMEX60DDU001011082 | AMEX60DDU001011082 |
| AMEX60DDU001030353 | AMEX60DDU001030353 |
| AMEX60DDU001009092 | LOC102461666[nr] |
| AMEX60DDU001016037 | LOC112543511[nr] |
| AMEX60DD053202 | AMEX60DD053202 |
| AMEX60DD025833 | RPS15A |
| AMEX60DDU001029598 | AMEX60DDU001029598 |
| AMEX60DD035661 | UY3_18610[nr] |
| AMEX60DD036044 | UY3_18610[nr] |
| AMEX60DDU001034289 | AMEX60DDU001034289 |
| AMEX60DD028127 | LOC107107659[nr]\|ZNF41[hs] |
| AMEX60DD056252 | LOC115093406[nr]\|CXCR1[hs] |
| AMEX60DDU001038623 | UY3_13263[nr] |
| AMEX60DDU001035503 | AMEX60DDU001035503 |
| AMEX60DD049283 | PAN3 |
| AMEX60DD023461 | TMEM43 |
| AMEX60DD041354 | AMEX60DD041354 |
| AMEX60DD042492 | ATG10 |
| AMEX60DDU001008822 | AMEX60DDU001008822 |
| AMEX60DDU001035285 | LOC106732794[nr] |
| AMEX60DD034775 | SNX5 |
| AMEX60DD011490 | AMEX60DD011490 |
| AMEX60DDU001029395 | AMEX60DDU001029395 |
| AMEX60DDU001006352 | AMEX60DDU001006352 |
| AMEX60DDU001021540 | AMEX60DDU001021540 |
| AMEX60DDU001022952 | AMEX60DDU001022952 |
| AMEX60DD039200 | LOC102444972[nr] |
| AMEX60DDU001018572 | AMEX60DDU001018572 |
| AMEX60DDU001004947 | AMEX60DDU001004947 |
| AMEX60DDU001040270 | AMEX60DDU001040270 |
| AMEX60DDU001037668 | LOC112993890[nr]\|A2M[hs] |

| | |
|---|---|
| AMEX60DD038301 | LY86[nr] |
| AMEX60DDU001003812 | AMEX60DDU001003812 |
| AMEX60DDU001004459 | VMD2[nr] |
| AMEX60DDU001018933 | AMEX60DDU001018933 |
| AMEX60DDU001024084 | AMEX60DDU001024084 |
| AMEX60DDU001035277 | UY3_00202[nr] |
| AMEX60DDU001011476 | AMEX60DDU001011476 |
| AMEX60DDU001038432 | AMEX60DDU001038432 |
| AMEX60DD055674 | ITGA6 |
| AMEX60DDU001028490 | D9C73_028124[nr] |
| AMEX60DDU001002230 | AMEX60DDU001002230 |
| AMEX60DDU001040297 | AMEX60DDU001040297 |
| AMEX60DD006478 | RIBC2 |
| AMEX60DD028271 | STX1B |
| AMEX60DD010142 | LOC115087353[nr]\|ARF3[hs] |
| AMEX60DD010499 | ATF6B |
| AMEX60DDU001010427 | AMEX60DDU001010427 |
| AMEX60DDU001034403 | AMEX60DDU001034403 |
| AMEX60DD009914 | AMEX60DD009914 |
| AMEX60DDU001020859 | AMEX60DDU001020859 |
| AMEX60DD029167 | RANGAP1 |
| AMEX60DDU001029318 | AMEX60DDU001029318 |
| AMEX60DD014495 | AMEX60DD014495 |
| AMEX60DD028936 | AMEX60DD028936 |
| AMEX60DD034543 | AMEX60DD034543 |
| AMEX60DD026697 | LOC114595149[nr] |
| AMEX60DDU001031681 | UY3_10192[nr] |
| AMEX60DDU001032021 | AMEX60DDU001032021 |
| AMEX60DD046586 | GLIPR1L1[nr] |
| AMEX60DDU001006153 | AMEX60DDU001006153 |
| AMEX60DDU001038617 | LOC112545658[nr] |
| AMEX60DD019213 | AMEX60DD019213 |
| AMEX60DD037626 | LOC112547415[nr] |
| AMEX60DDU001012446 | AMEX60DDU001012446 |
| AMEX60DDU001030072 | AMEX60DDU001030072 |
| AMEX60DD036982 | AMEX60DD036982 |
| AMEX60DDU001020449 | LOC114842160[nr]\|ERV3-2[hs] |
| AMEX60DDU001029445 | AMEX60DDU001029445 |
| AMEX60DD011099 | AMEX60DD011099 |
| AMEX60DD049931 | LOC111947684[nr] |
| AMEX60DD021884 | GPR158 |
| AMEX60DD030465 | PHETA2.L[nr]\|PHETA1[hs] |
| AMEX60DD033034 | LOC101948689[nr]\|WDCP[hs] |
| AMEX60DD022061 | TMEM42[nr] |
| AMEX60DD004115 | AMEX60DD004115 |

| | |
|---|---|
| AMEX60DDU001028049 | LOC114021281[nr] |
| AMEX60DDU001034359 | LOC115361035[nr] |
| AMEX60DD015750 | CFAP126 |
| AMEX60DD031095 | AMEX60DD031095 |
| AMEX60DD055553 | UBE2E3 |
| AMEX60DD030990 | MBTD1[hs] |
| AMEX60DD046942 | LOC101401862[nr] |
| AMEX60DD053491 | GRAMD1B |
| AMEX60DD053400 | EEF1AKMT2 |
| AMEX60DDU001034602 | AMEX60DDU001034602 |
| AMEX60DD017734 | RPGRIP1L |
| AMEX60DDU001032367 | AMEX60DDU001032367 |
| AMEX60DDU001001117 | AMEX60DDU001001117 |
| AMEX60DDU001007962 | SPECC1[nr] |
| AMEX60DD022813 | XELAEV_18033097MG[nr] |
| AMEX60DD056196 | LOC104309823[nr]\|CYP27C1[hs] |
| AMEX60DDU001024549 | E1301_TTI003913[nr] |
| AMEX60DDU001014437 | LOC107375903[nr] |
| AMEX60DD018044 | RABAC1 |
| AMEX60DDU001007278 | LOC108715449[nr] |
| AMEX60DD026092 | LOC115083911[nr] |
| AMEX60DDU001010566 | AMEX60DDU001010566 |
| AMEX60DD042749 | LOC115073374[nr] |
| AMEX60DDU001015019 | AMEX60DDU001015019 |
| AMEX60DD046293 | SMYD5 |
| AMEX60DD054643 | MED13 |
| AMEX60DDU001030377 | AMEX60DDU001030377 |
| AMEX60DDU001032359 | LOC111194348[nr] |
| AMEX60DDU001003198 | AMEX60DDU001003198 |
| AMEX60DDU001009585 | AMEX60DDU001009585 |
| AMEX60DDU001026260 | AMEX60DDU001026260 |
| AMEX60DD036797 | AMEX60DD036797 |
| AMEX60DD009127 | LOC115078641[nr]\|ASTL[hs] |
| AMEX60DD047482 | AMEX60DD047482 |
| AMEX60DDU001001032 | AMEX60DDU001001032 |
| AMEX60DD044384 | ANKRD17 |
| AMEX60DDU001018314 | AMEX60DDU001018314 |
| AMEX60DDU001019758 | AMEX60DDU001019758 |
| AMEX60DD054961 | AMEX60DD054961 |
| AMEX60DD029554 | AMEX60DD029554 |
| AMEX60DDU001024470 | AMEX60DDU001024470 |
| AMEX60DDU001025949 | AMEX60DDU001025949 |
| AMEX60DD056792 | AMEX60DD056792 |
| AMEX60DD043157 | KLF9 |
| AMEX60DDU001014825 | AMEX60DDU001014825 |

| | |
| --- | --- |
| AMEX60DD010350 | GABBR1 |
| AMEX60DDU001013757 | AMEX60DDU001013757 |
| AMEX60DDU001004311 | AMEX60DDU001004311 |
| AMEX60DDU001007755 | AMEX60DDU001007755 |
| AMEX60DDU001004957 | AMEX60DDU001004957 |
| AMEX60DD056402 | AMEX60DD056402 |
| AMEX60DDU001001377 | N/A |
| AMEX60DD038133 | AMEX60DD038133 |
| AMEX60DDU001030818 | AMEX60DDU001030818 |
| AMEX60DD005103 | D9C73_028124[nr] |
| AMEX60DD008386 | AMEX60DD008386 |
| AMEX60DD036183 | AMEX60DD036183 |
| AMEX60DDU001040291 | LOC100491442[nr]\|HARBI1[hs] |
| AMEX60DDU001030844 | LOC115401458[nr] |
| AMEX60DD049015 | FNDC3A |
| AMEX60DD007327 | AMEX60DD007327 |
| AMEX60DD050353 | FNBP1 |
| AMEX60DDU001019187 | AMEX60DDU001019187 |
| AMEX60DD040209 | AMEX60DD040209 |
| AMEX60DD001772 | AMEX60DD001772 |
| AMEX60DDU001008221 | AMEX60DDU001008221 |
| AMEX60DDU001040280 | AMEX60DDU001040280 |
| AMEX60DD025373 | TMEM179B |
| AMEX60DD034198 | GPR6 |
| AMEX60DD055561 | CCDC141[nr] |
| AMEX60DDU001008602 | AMEX60DDU001008602 |
| AMEX60DDU001038962 | AMEX60DDU001038962 |
| AMEX60DD028535 | LOC110073364[nr]\|RBM12[hs] |
| AMEX60DDU001039135 | LOC115426258[nr] |
| AMEX60DD016166 | AMEX60DD016166 |
| AMEX60DDU001027623 | AMEX60DDU001027623 |
| AMEX60DD042571 | ARRDC3 |
| AMEX60DDU001005281 | AMEX60DDU001005281 |
| AMEX60DDU001019393 | AMEX60DDU001019393 |
| AMEX60DDU001039622 | AMEX60DDU001039622 |
| AMEX60DD020542 | MYL3[nr] |
| AMEX60DD008961 | N338_10798[nr] |
| AMEX60DD049375 | PARP4 |
| AMEX60DD045074 | MND1 |
| AMEX60DD003162 | LOC115099084[nr]\|RTP3[hs] |
| AMEX60DD020434 | LOC115075866[nr] |
| AMEX60DD047670 | SRPX |
| AMEX60DD024648 | AMEX60DD024648 |
| AMEX60DDU001011304 | AMEX60DDU001011304 |
| AMEX60DD037109 | LOC108794568[nr]\|ALG13[hs] |

| | |
|---|---|
| AMEX60DDU001040063 | AMEX60DDU001040063 |
| AMEX60DDU001014447 | AMEX60DDU001014447 |
| AMEX60DD023877 | SLC25A26 |
| AMEX60DDU001024429 | AMEX60DDU001024429 |
| AMEX60DDU001034727 | AMEX60DDU001034727 |
| AMEX60DD034433 | ACOXL |
| AMEX60DDU001041873 | E1301_TTI003913[nr] |
| AMEX60DDU001003836 | AMEX60DDU001003836 |
| AMEX60DD009648 | LOC108702184[nr] |
| AMEX60DD051381 | LOC115470590[nr]\|HARBI1[hs] |
| AMEX60DDU001013802 | AMEX60DDU001013802 |
| AMEX60DDU001029684 | AMEX60DDU001029684 |
| AMEX60DD001892 | DPX16_0184[nr] |
| AMEX60DD011528 | D9C73_028124[nr] |
| AMEX60DDU001012661 | AMEX60DDU001012661 |
| AMEX60DD015643 | LOC115095329[nr]\|HSD17B2[hs] |
| AMEX60DDU001020609 | AMEX60DDU001020609 |
| AMEX60DDU001000486 | LOC112545447[nr] |
| AMEX60DD006308 | DOCK4 |
| AMEX60DDU001004447 | AMEX60DDU001004447 |
| AMEX60DDU001001874 | AMEX60DDU001001874 |
| AMEX60DD011362 | AMEX60DD011362 |
| AMEX60DDU001028240 | AMEX60DDU001028240 |
| AMEX60DD037086 | MAGT1 |
| AMEX60DDU001023193 | AMEX60DDU001023193 |
| AMEX60DDU001039356 | AMEX60DDU001039356 |
| AMEX60DDU001025389 | AMEX60DDU001025389 |
| AMEX60DDU001002824 | AMEX60DDU001002824 |
| AMEX60DD034577 | SMOC2 |
| AMEX60DDU001014431 | LOC108261387[nr] |
| AMEX60DDU001041145 | LOC107575093[nr] |
| AMEX60DD025584 | AMEX60DD025584 |
| AMEX60DDU001022688 | LOC106731654[nr] |
| AMEX60DDU001017142 | LOC101944505[nr] |
| AMEX60DD035584 | AMEX60DD035584 |
| AMEX60DDU001042122 | LOC115084588[nr] |
| AMEX60DD001043 | AMEX60DD001043 |
| AMEX60DDU001010923 | AMEX60DDU001010923 |
| AMEX60DD019679 | AMEX60DD019679 |
| AMEX60DDU001029551 | AMEX60DDU001029551 |
| AMEX60DDU001033820 | LOC108264069[nr] |
| AMEX60DDU001023415 | AMEX60DDU001023415 |
| AMEX60DD004625 | DDB1[nr] |
| AMEX60DD053859 | DPAGT1 |
| AMEX60DDU001032784 | AMEX60DDU001032784 |

| | |
| --- | --- |
| AMEX60DDU001020061 | AMEX60DDU001020061 |
| AMEX60DDU001001884 | AMEX60DDU001001884 |
| AMEX60DDU001002858 | AMEX60DDU001002858 |
| AMEX60DD013259 | D9C73_028119[nr] |
| AMEX60DDU001018226 | AMEX60DDU001018226 |
| AMEX60DD006790 | REP15 |
| AMEX60DD006062 | AMEX60DD006062 |
| AMEX60DDU001006685 | AMEX60DDU001006685 |
| AMEX60DD025538 | TREX2 |
| AMEX60DDU001014875 | AMEX60DDU001014875 |
| AMEX60DDU001000432 | AMEX60DDU001000432 |
| AMEX60DD004049 | LOC108408014[nr]\|SCAPER[hs] |
| AMEX60DDU001000925 | SLC35E2B |
| AMEX60DDU001012457 | PEG10 |
| AMEX60DD037769 | LOC116229565[nr]\|NIPA2[hs] |
| AMEX60DDU001034934 | AMEX60DDU001034934 |
| AMEX60DD016737 | LOC115470863[nr]\|CES2[hs] |
| AMEX60DD037646 | SYTL4 |
| AMEX60DDU001020185 | AMEX60DDU001020185 |
| AMEX60DDU001003444 | AMEX60DDU001003444 |
| AMEX60DDU001035458 | AMEX60DDU001035458 |
| AMEX60DDU001031269 | AMEX60DDU001031269 |
| AMEX60DD033090 | HS1BP3 |
| AMEX60DDU001023470 | AMEX60DDU001023470 |
| AMEX60DDU001010091 | TXNIP |
| AMEX60DDU001012279 | AMEX60DDU001012279 |
| AMEX60DD020746 | AMEX60DD020746 |
| AMEX60DD021607 | AMEX60DD021607 |
| AMEX60DD022822 | AMEX60DD022822 |
| AMEX60DD023560 | AMEX60DD023560 |
| AMEX60DD014382 | MEX3D |
| AMEX60DD026202 | SLC4A2 |
| AMEX60DD021264 | CRYM |
| AMEX60DD001198 | AMEX60DD001198 |
| AMEX60DD042126 | WEE2-AS1[hs] |
| AMEX60DD045792 | SLIT2 |
| AMEX60DDU001034686 | AMEX60DDU001034686 |
| AMEX60DD039349 | AMEX60DD039349 |
| AMEX60DDU001028076 | AMEX60DDU001028076 |
| AMEX60DDU001005844 | LOC106732742[nr] |
| AMEX60DD006477 | AMEX60DD006477 |
| AMEX60DDU001020895 | LOC102461666[nr] |
| AMEX60DDU001008770 | LOC102365706[nr]\|CYB5R1[hs] |
| AMEX60DDU001024397 | AMEX60DDU001024397 |
| AMEX60DDU001013896 | AMEX60DDU001013896 |

| | |
|---|---|
| AMEX60DDU001038732 | AMEX60DDU001038732 |
| AMEX60DD008757 | ILRUN |
| AMEX60DDU001040473 | AMEX60DDU001040473 |
| AMEX60DDU001038976 | AMEX60DDU001038976 |
| AMEX60DDU001021250 | AMEX60DDU001021250 |
| AMEX60DD040206 | AMEX60DD040206 |
| AMEX60DDU001006281 | AMEX60DDU001006281 |
| AMEX60DD005041 | AMEX60DD005041 |
| AMEX60DDU001000181 | AMEX60DDU001000181 |
| AMEX60DDU001009324 | AMEX60DDU001009324 |
| AMEX60DD043204 | AMEX60DD043204 |
| AMEX60DD040879 | LOC114595135[nr] |
| AMEX60DDU001018374 | AMEX60DDU001018374 |
| AMEX60DDU001018238 | AMEX60DDU001018238 |
| AMEX60DD014051 | AMEX60DD014051 |
| AMEX60DD043472 | AMEX60DD043472 |
| AMEX60DDU001026698 | LOC108698892[nr] |
| AMEX60DD024217 | INKA1 |
| AMEX60DDU001013267 | AMEX60DDU001013267 |
| AMEX60DDU001034455 | AMEX60DDU001034455 |
| AMEX60DD019750 | ATPAF1 |
| AMEX60DDU001036152 | AMEX60DDU001036152 |
| AMEX60DD047767 | LOC104412085[nr]\|CYFIP1[hs] |
| AMEX60DD027113 | FNDC11 |
| AMEX60DD055045 | INO80D |
| AMEX60DDU001034810 | AMEX60DDU001034810 |
| AMEX60DD022435 | AMEX60DD022435 |
| AMEX60DDU001041975 | AMEX60DDU001041975 |
| AMEX60DD023462 | AMEX60DD023462 |
| AMEX60DDU001001331 | AMEX60DDU001001331 |
| AMEX60DDU001000387 | TNFRSF1A |
| AMEX60DDU001004150 | AMEX60DDU001004150 |
| AMEX60DDU001001007 | LOC102461666[nr] |
| AMEX60DD002035 | XRN1 |
| AMEX60DDU001038841 | AMEX60DDU001038841 |
| AMEX60DD028541 | NFS1[nr] |
| AMEX60DD031558 | AMEX60DD031558 |
| AMEX60DD020660 | GNPTG |
| AMEX60DDU001003677 | LOC111606787[nr]\|ENV[hs] |
| AMEX60DDU001023149 | LOC112842401[nr]\|ENV[hs] |
| AMEX60DD036452 | LXN[nr] |
| AMEX60DD026260 | LOC112061046[nr]\|ZKSCAN1[hs] |
| AMEX60DDU001033143 | A6R68_08356[nr]\|ARPC5[hs] |
| AMEX60DD014232 | LOC102461666[nr] |
| AMEX60DDU001007984 | AMEX60DDU001007984 |

| | |
|---|---|
| AMEX60DDU001040531 | AMEX60DDU001040531 |
| AMEX60DD046490 | LOC108415604[nr]\|PRDM9[hs] |
| AMEX60DDU001001537 | AMEX60DDU001001537 |
| AMEX60DD046286 | LOC107380359[nr] |
| AMEX60DDU001031695 | AMEX60DDU001031695 |
| AMEX60DD054415 | AMEX60DD054415 |
| AMEX60DD054418 | AMEX60DD054418 |
| AMEX60DD027266 | ATP5F1E |
| AMEX60DDU001038474 | LOC106702273[nr]\|ENV[hs] |
| AMEX60DDU001028496 | AMEX60DDU001028496 |
| AMEX60DD015830 | ADCY7 |
| AMEX60DDU001012321 | AMEX60DDU001012321 |
| AMEX60DDU001011549 | AMEX60DDU001011549 |
| AMEX60DD037975 | IP6K3[nr] |
| AMEX60DDU001010171 | LOC106732754[nr] |
| AMEX60DD007165 | LPXN |
| AMEX60DD032802 | LOC103181157[nr] |
| AMEX60DD050685 | SEC16A |
| AMEX60DDU001000244 | AMEX60DDU001000244 |
| AMEX60DDU001038024 | AMEX60DDU001038024 |
| AMEX60DD041241 | AMEX60DD041241 |
| AMEX60DDU001018813 | AMEX60DDU001018813 |
| AMEX60DD016495 | XELAEV_18037715MG[nr] |
| AMEX60DDU001011616 | AMEX60DDU001011616 |
| AMEX60DDU001022640 | AMEX60DDU001022640 |
| AMEX60DDU001028156 | AMEX60DDU001028156 |
| AMEX60DDU001037604 | AMEX60DDU001037604 |
| AMEX60DDU001038054 | VMD2[nr] |
| AMEX60DD014694 | PHYPO_G00119530[nr]\|RPS28[hs] |
| AMEX60DDU001037318 | LOC108784099[nr]\|HARBI1[hs] |
| AMEX60DDU001025641 | LOC108800739[nr] |
| AMEX60DDU001032867 | PARPI_0001613[nr] |
| AMEX60DDU001034850 | LOC115470720[nr] |
| AMEX60DDU001039034 | PARPI_0027357[nr] |
| AMEX60DD010725 | LOC115466278[nr]\|CCN1[hs] |
| AMEX60DD048110 | E1301_TTI023775[nr] |
| AMEX60DDU001020046 | AMEX60DDU001020046 |
| AMEX60DDU001034115 | LOC115088534[nr]\|HARBI1[hs] |
| AMEX60DDU001028187 | AMEX60DDU001028187 |
| AMEX60DDU001024613 | AMEX60DDU001024613 |
| AMEX60DD055810 | CCDC148 |
| AMEX60DDU001007406 | AMEX60DDU001007406 |
| AMEX60DDU001008696 | FQN60_005362[nr] |
| AMEX60DD050523 | AMEX60DD050523 |
| AMEX60DDU001018013 | AMEX60DDU001018013 |

| | |
|---|---|
| AMEX60DD030284 | C1QTNF2.L[nr]\|C1QTNF2[hs] |
| AMEX60DDU001003901 | AMEX60DDU001003901 |
| AMEX60DD049230 | LOC104073216[nr]\|PDS5B[hs] |
| AMEX60DDU001037629 | AMEX60DDU001037629 |
| AMEX60DDU001018265 | AMEX60DDU001018265 |
| AMEX60DDU001041903 | LOC114162038[nr] |
| AMEX60DDU001007957 | AMEX60DDU001007957 |
| AMEX60DD048309 | PROS1 |
| AMEX60DDU001029767 | AMEX60DDU001029767 |
| AMEX60DDU001031422 | LOC109200410[nr] |
| AMEX60DDU001030728 | AMEX60DDU001030728 |
| AMEX60DDU001026969 | LOC112545447[nr] |
| AMEX60DDU001024220 | C4ORF47.L[nr]\|C4ORF47[hs] |
| AMEX60DD022605 | ASTE1 |
| AMEX60DD032808 | PINX1 |
| AMEX60DDU001006693 | AMEX60DDU001006693 |
| AMEX60DDU001032214 | XELAEV_18024780MG[nr] |
| AMEX60DDU001011663 | AMEX60DDU001011663 |
| AMEX60DDU001034798 | AMEX60DDU001034798 |
| AMEX60DDU001025171 | AMEX60DDU001025171 |
| AMEX60DDU001018981 | AMEX60DDU001018981 |
| AMEX60DDU001022931 | AMEX60DDU001022931 |
| AMEX60DDU001003545 | AMEX60DDU001003545 |
| AMEX60DDU001012788 | AMEX60DDU001012788 |
| AMEX60DD010338 | THRA[hs] |
| AMEX60DDU001001048 | AMEX60DDU001001048 |
| AMEX60DD041228 | AMEX60DD041228 |
| AMEX60DDU001024730 | AMEX60DDU001024730 |
| AMEX60DDU001010039 | AMEX60DDU001010039 |
| AMEX60DD050823 | AMEX60DD050823 |
| AMEX60DD025808 | AMEX60DD025808 |
| AMEX60DD043734 | BMP2K |
| AMEX60DDU001013744 | AMEX60DDU001013744 |
| AMEX60DD041943 | LOC115082653[nr]\|RICTOR[hs] |
| AMEX60DD036593 | LOC114039397[nr]\|ZSCAN31[hs] |
| AMEX60DDU001016329 | AMEX60DDU001016329 |
| AMEX60DDU001029957 | CTDP1 |
| AMEX60DDU001002131 | AMEX60DDU001002131 |
| AMEX60DD004517 | CHK1[nr] |
| AMEX60DD004636 | AMEX60DD004636 |
| AMEX60DDU001001468 | AMEX60DDU001001468 |
| AMEX60DDU001009335 | AMEX60DDU001009335 |
| AMEX60DDU001034136 | LOC115371064[nr] |
| AMEX60DDU001033676 | AMEX60DDU001033676 |
| AMEX60DDU001026762 | AMEX60DDU001026762 |

| | |
|---|---|
| AMEX60DDU001021356 | AMEX60DDU001021356 |
| AMEX60DDU001016478 | AMEX60DDU001016478 |
| AMEX60DDU001009327 | AMEX60DDU001009327 |
| AMEX60DDU001002006 | LOC107982642[nr] |
| AMEX60DD016907 | NCSTN |
| AMEX60DD054720 | AMEX60DD054720 |
| AMEX60DD018194 | LOC116152643[nr]\|CBWD2[hs] |
| AMEX60DDU001024434 | AMEX60DDU001024434 |
| AMEX60DD047168 | GET1 |
| AMEX60DD012923 | LOC362803[nr] |
| AMEX60DDU001005402 | AMEX60DDU001005402 |
| AMEX60DD020036 | PTPRF |
| AMEX60DD038725 | ICE1 |
| AMEX60DDU001009888 | AMEX60DDU001009888 |
| AMEX60DDU001034267 | AMEX60DDU001034267 |
| AMEX60DD002025 | RNF7 |
| AMEX60DD007321 | TMEM134 |
| AMEX60DD030116 | TNIP1 |
| AMEX60DDU001025726 | AMEX60DDU001025726 |
| AMEX60DDU001039170 | AMEX60DDU001039170 |
| AMEX60DD056690 | LOC114789697[nr]\|ZNF420[hs] |
| AMEX60DD031786 | AMEX60DD031786 |
| AMEX60DD041234 | AMEX60DD041234 |
| AMEX60DDU001021508 | AMEX60DDU001021508 |
| AMEX60DD033352 | AMEX60DD033352 |
| AMEX60DD036939 | LOC111834194[nr] |
| AMEX60DDU001023162 | AMEX60DDU001023162 |
| AMEX60DDU001039459 | AMEX60DDU001039459 |
| AMEX60DD004506 | AMEX60DD004506 |
| AMEX60DDU001001337 | AMEX60DDU001001337 |
| AMEX60DDU001000546 | AMEX60DDU001000546 |
| AMEX60DD055159 | GULP1 |
| AMEX60DD013529 | AMEX60DD013529 |
| AMEX60DD014806 | AMEX60DD014806 |
| AMEX60DDU001000944 | LOC106705353[nr] |
| AMEX60DD025573 | AMEX60DD025573 |
| AMEX60DDU001013805 | AMEX60DDU001013805 |
| AMEX60DD002499 | AMEX60DD002499 |
| AMEX60DD036142 | RAB3GAP2 |
| AMEX60DDU001020531 | AMEX60DDU001020531 |
| AMEX60DDU001031400 | AMEX60DDU001031400 |
| AMEX60DDU001030978 | AMEX60DDU001030978 |
| AMEX60DD030940 | AMEX60DD030940 |
| AMEX60DDU001020816 | AMEX60DDU001020816 |
| AMEX60DDU001014047 | LOC112545447[nr] |

| | |
|---|---|
| AMEX60DD025643 | D4764_20G0009750[nr] |
| AMEX60DD038854 | ANKH |
| AMEX60DD009588 | LOC102355095[nr]\|TWSG1[hs] |
| AMEX60DDU001020939 | AMEX60DDU001020939 |
| AMEX60DDU001022150 | AMEX60DDU001022150 |
| AMEX60DD040963 | AMEX60DD040963 |
| AMEX60DD014545 | LOC115638774[nr] |
| AMEX60DDU001024920 | AMEX60DDU001024920 |
| AMEX60DDU001010816 | AMEX60DDU001010816 |
| AMEX60DDU001017116 | AMEX60DDU001017116 |
| AMEX60DD038111 | AMEX60DD038111 |
| AMEX60DDU001012826 | AMEX60DDU001012826 |
| AMEX60DDU001039082 | AMEX60DDU001039082 |
| AMEX60DDU001013948 | AMEX60DDU001013948 |
| AMEX60DDU001009416 | AMEX60DDU001009416 |
| AMEX60DD006157 | DR999_PMT03247[nr]\|NT5C1A[hs] |
| AMEX60DD035243 | LGALS8[nr] |
| AMEX60DDU001010614 | AMEX60DDU001010614 |
| AMEX60DD028592 | AMEX60DD028592 |
| AMEX60DDU001037351 | LOC113997443[nr] |
| AMEX60DD019578 | CZIB[nr] |
| AMEX60DDU001020180 | AMEX60DDU001020180 |
| AMEX60DDU001036305 | AMEX60DDU001036305 |
| AMEX60DDU001019877 | AMEX60DDU001019877 |
| AMEX60DDU001019474 | AMEX60DDU001019474 |
| AMEX60DDU001036738 | AMEX60DDU001036738 |
| AMEX60DDU001003517 | AMEX60DDU001003517 |
| AMEX60DD008995 | AMEX60DD008995 |
| AMEX60DDU001019336 | AMEX60DDU001019336 |
| AMEX60DDU001012473 | LOC102461666[nr] |
| AMEX60DDU001032631 | LOC106702022[nr]\|ENV[hs] |
| AMEX60DD003952 | NEIL1 |
| AMEX60DDU001019082 | AMEX60DDU001019082 |
| AMEX60DDU001017468 | AMEX60DDU001017468 |
| AMEX60DDU001004905 | RTL1[hs] |
| AMEX60DDU001005004 | AMEX60DDU001005004 |
| AMEX60DDU001010513 | AMEX60DDU001010513 |
| AMEX60DDU001012089 | AMEX60DDU001012089 |
| AMEX60DDU001015358 | AMEX60DDU001015358 |
| AMEX60DDU001027013 | AMEX60DDU001027013 |
| AMEX60DDU001035107 | AMEX60DDU001035107 |
| AMEX60DDU001017812 | AMEX60DDU001017812 |
| AMEX60DD039027 | LOC102361187[nr] |
| AMEX60DD012735 | AMEX60DD012735 |
| AMEX60DD012266 | CLEC14A |

| | |
| --- | --- |
| AMEX60DDU001021171 | AMEX60DDU001021171 |
| AMEX60DD037747 | TRMT12[hs] |
| AMEX60DD002962 | ENTPD4 |
| AMEX60DD010561 | LOC115085686[nr]\|BTN2A1[hs] |
| AMEX60DDU001016239 | AMEX60DDU001016239 |
| AMEX60DD020101 | AMEX60DD020101 |
| AMEX60DDU001005417 | UY3_18610[nr] |
| AMEX60DD028686 | AMEX60DD028686 |
| AMEX60DD053791 | AMEX60DD053791 |
| AMEX60DDU001033746 | AMEX60DDU001033746 |
| AMEX60DD018539 | CDC73 |
| AMEX60DDU001021057 | AMEX60DDU001021057 |
| AMEX60DD046843 | HAO2.S[nr]\|HAO2[hs] |
| AMEX60DDU001012979 | DNTS_016476[nr] |
| AMEX60DD017482 | LOC102562781[nr]\|ZNF154[hs] |
| AMEX60DDU001006683 | AMEX60DDU001006683 |
| AMEX60DD014474 | AMEX60DD014474 |
| AMEX60DDU001027846 | LOC109200410[nr]\|LOC105373926[hs] |
| AMEX60DD052219 | RPS24 |
| AMEX60DD016168 | LOC102351696[nr]\|LOC100130764[hs] |
| AMEX60DDU001024732 | LOC112543511[nr] |
| AMEX60DD003526 | ALDH1A3[nr] |
| AMEX60DD035755 | LOC102457499[nr]\|BDH1[hs] |
| AMEX60DDU001018042 | AMEX60DDU001018042 |
| AMEX60DD021968 | CPVL[hs] |
| AMEX60DDU001009146 | AMEX60DDU001009146 |
| AMEX60DD049376 | LOC115458756[nr]\|PARP4[hs] |
| AMEX60DD040714 | GPT.L[nr]\|GPT2[hs] |
| AMEX60DDU001022422 | LOC115384260[nr] |
| AMEX60DDU001013941 | LOC115424892[nr] |
| AMEX60DD014665 | LOC115081566[nr]\|CTXN1[hs] |
| AMEX60DD038504 | AMEX60DD038504 |
| AMEX60DD021464 | MRTFB |
| AMEX60DDU001008554 | AMEX60DDU001008554 |
| AMEX60DD031928 | AMEX60DD031928 |
| AMEX60DDU001023964 | AMEX60DDU001023964 |
| AMEX60DD037845 | LOC115463707[nr]\|ZNF12[hs] |
| AMEX60DDU001029607 | AMEX60DDU001029607 |
| AMEX60DDU001017106 | LOC112547415[nr] |
| AMEX60DDU001027077 | AMEX60DDU001027077 |
| AMEX60DDU001007540 | AMEX60DDU001007540 |
| AMEX60DD049787 | LOC102935385[nr]\|COA4[hs] |
| AMEX60DDU001035778 | AMEX60DDU001035778 |
| AMEX60DDU001021327 | AMEX60DDU001021327 |
| AMEX60DDU001024658 | AMEX60DDU001024658 |

| | |
| --- | --- |
| AMEX60DD016319 | SNRNP70[nr] |
| AMEX60DDU001012958 | AMEX60DDU001012958 |
| AMEX60DDU001039926 | LOC112543511[nr] |
| AMEX60DDU001009628 | UY3_01552[nr] |
| AMEX60DD011180 | LOC115088534[nr]\|HARBI1[hs] |
| AMEX60DDU001005921 | AMEX60DDU001005921 |
| AMEX60DD031447 | BIRC5 |
| AMEX60DDU001014382 | AMEX60DDU001014382 |
| AMEX60DD014148 | AMEX60DD014148 |
| AMEX60DD013452 | MED11 |
| AMEX60DD015799 | LOC115094715[nr]\|ZNF783[hs] |
| AMEX60DDU001012818 | AMEX60DDU001012818 |
| AMEX60DDU001024255 | CLDND1 |
| AMEX60DD009984 | SOST[nr] |
| AMEX60DDU001007681 | LOC106733090[nr] |
| AMEX60DD034297 | OPRM1[hs] |
| AMEX60DDU001033968 | AMEX60DDU001033968 |
| AMEX60DDU001034385 | AMEX60DDU001034385 |
| AMEX60DD051011 | AMEX60DD051011 |
| AMEX60DDU001011029 | AMEX60DDU001011029 |
| AMEX60DD048541 | PRKX |
| AMEX60DD007044 | WDR91 |
| AMEX60DDU001032644 | AMEX60DDU001032644 |
| AMEX60DDU001036339 | UY3_05952[nr] |
| AMEX60DD005236 | DR999_PMT01265[nr]\|CHST1[hs] |
| AMEX60DDU001005438 | LOC104168806[nr]\|ATP9B[hs] |
| AMEX60DDU001006666 | GSONMT00048522001[nr] |
| AMEX60DD034595 | PCNX2 |
| AMEX60DDU001009218 | LOC112543511[nr] |
| AMEX60DD008822 | AMEX60DD008822 |
| AMEX60DD015611 | RFWD3[hs] |
| AMEX60DD012931 | NEURL4[nr] |
| AMEX60DD016785 | PAQR6 |
| AMEX60DD023316 | NDUFAF3 |
| AMEX60DD010441 | AMEX60DD010441 |
| AMEX60DD037091 | ATP7A |
| AMEX60DDU001037745 | AMEX60DDU001037745 |
| AMEX60DDU001011483 | PARPI_0013587[nr] |
| AMEX60DDU001018592 | AMEX60DDU001018592 |
| AMEX60DDU001000026 | LOC111947635[nr] |
| AMEX60DDU001016420 | AMEX60DDU001016420 |
| AMEX60DDU001014286 | AMEX60DDU001014286 |
| AMEX60DD042588 | MCTP1 |
| AMEX60DD020109 | LOC114789635[nr] |
| AMEX60DDU001033569 | AMEX60DDU001033569 |

| | |
|---|---|
| AMEX60DD049704 | LOC108934209[nr] |
| AMEX60DDU001017431 | AMEX60DDU001017431 |
| AMEX60DDU001014564 | AMEX60DDU001014564 |
| AMEX60DDU001001696 | AMEX60DDU001001696 |
| AMEX60DDU001017636 | AMEX60DDU001017636 |
| AMEX60DD004004 | VPS13C |
| AMEX60DDU001020858 | AMEX60DDU001020858 |
| AMEX60DD045252 | NEK1 |
| AMEX60DDU001038985 | LOC115400030[nr] |
| AMEX60DDU001017282 | LOC101944505[nr] |
| AMEX60DDU001036219 | AMEX60DDU001036219 |
| AMEX60DD017594 | AMEX60DD017594 |
| AMEX60DDU001037716 | LOC112842973[nr] |
| AMEX60DDU001018395 | LOC103467588[nr]\|TNNC1[hs] |
| AMEX60DDU001026510 | LOC115084588[nr] |
| AMEX60DD028262 | LOC115473730[nr]\|PRF1[hs] |
| AMEX60DD045766 | AMEX60DD045766 |
| AMEX60DDU001020133 | AMEX60DDU001020133 |
| AMEX60DD032437 | LOC115080644[nr] |
| AMEX60DDU001000859 | AMEX60DDU001000859 |
| AMEX60DDU001013545 | AMEX60DDU001013545 |
| AMEX60DDU001010410 | LOC112545447[nr] |
| AMEX60DD039156 | LOC115475927[nr]\|GRHPR[hs] |
| AMEX60DDU001020771 | AMEX60DDU001020771 |
| AMEX60DDU001003227 | AMEX60DDU001003227 |
| AMEX60DD008763 | AMEX60DD008763 |
| AMEX60DD025160 | CDCA5 |
| AMEX60DD011643 | GNAO1[nr] |
| AMEX60DD035376 | AMEX60DD035376 |
| AMEX60DD050541 | RPL35[hs] |
| AMEX60DD004583 | INCENP.L[nr]\|INCENP[hs] |
| AMEX60DD019350 | LEPROT |
| AMEX60DD016738 | LOC102079249[nr] |
| AMEX60DD050155 | AMEX60DD050155 |
| AMEX60DD028956 | PCBD2[nr] |
| AMEX60DD036700 | LOC107109176[nr] |
| AMEX60DD036551 | AMEX60DD036551 |
| AMEX60DDU001025435 | AMEX60DDU001025435 |
| AMEX60DD003951 | MAN2C1 |
| AMEX60DDU001025008 | AMEX60DDU001025008 |
| AMEX60DDU001002350 | AMEX60DDU001002350 |
| AMEX60DDU001032393 | AMEX60DDU001032393 |
| AMEX60DDU001000542 | HHIPL1 |
| AMEX60DD016563 | SPHK2.S[nr]\|SPHK2[hs] |
| AMEX60DD010067 | AMEX60DD010067 |

| | |
|---|---|
| AMEX60DD052703 | JAKMIP3 |
| AMEX60DD044864 | UY3_00081[nr] |
| AMEX60DD032430 | LOC102936329[nr]\|NLRP12[hs] |
| AMEX60DD045990 | E1301_TTI021299[nr] |
| AMEX60DD033970 | PM20D2 |
| AMEX60DDU001029952 | AMEX60DDU001029952 |
| AMEX60DD055480 | AMEX60DD055480 |
| AMEX60DD034651 | AMEX60DD034651 |
| AMEX60DDU001029081 | AMEX60DDU001029081 |
| AMEX60DDU001020149 | AMEX60DDU001020149 |
| AMEX60DD025317 | AMEX60DD025317 |
| AMEX60DD006287 | BEND7 |
| AMEX60DDU001037849 | AMEX60DDU001037849 |
| AMEX60DDU001031764 | AMEX60DDU001031764 |
| AMEX60DDU001038061 | LOC112547415[nr] |
| AMEX60DDU001024352 | AMEX60DDU001024352 |
| AMEX60DD028696 | RPRD1B |
| AMEX60DD043667 | LOC104152096[nr]\|RUFY3[hs] |
| AMEX60DD015441 | AMEX60DD015441 |
| AMEX60DD000592 | ARL6IP4 |
| AMEX60DDU001032507 | LOC115560418[nr] |
| AMEX60DD008101 | AMEX60DD008101 |
| AMEX60DD035695 | CD93 |
| AMEX60DDU001011396 | AMEX60DDU001011396 |
| AMEX60DDU001029594 | AMEX60DDU001029594 |
| AMEX60DD036599 | LOC115650587[nr] |
| AMEX60DD007604 | AMEX60DD007604 |
| AMEX60DDU001038218 | UY3_18195[nr] |
| AMEX60DDU001019909 | AMEX60DDU001019909 |
| AMEX60DDU001000722 | AMEX60DDU001000722 |
| AMEX60DD007819 | CCDC107[nr] |
| AMEX60DD041006 | AMEX60DD041006 |
| AMEX60DDU001041798 | AMEX60DDU001041798 |
| AMEX60DD024455 | BCKDHA |
| AMEX60DDU001038742 | AMEX60DDU001038742 |
| AMEX60DDU001042023 | AMEX60DDU001042023 |
| AMEX60DD014061 | AMEX60DD014061 |
| AMEX60DD043206 | AMEX60DD043206 |
| AMEX60DDU001039132 | AMEX60DDU001039132 |
| AMEX60DDU001032101 | AMEX60DDU001032101 |
| AMEX60DD056281 | DBR06_SOUSAS1710032[nr]\|CNOT9[hs] |
| AMEX60DD018568 | ODR4 |
| AMEX60DDU001009228 | AMEX60DDU001009228 |
| AMEX60DD047461 | AMEX60DD047461 |
| AMEX60DD055188 | ORMDL1 |

| | |
|---|---|
| AMEX60DDU001033547 | AMEX60DDU001033547 |
| AMEX60DDU001020752 | AMEX60DDU001020752 |
| AMEX60DDU001042076 | AMEX60DDU001042076 |
| AMEX60DDU001024757 | AMEX60DDU001024757 |
| AMEX60DDU001004308 | AMEX60DDU001004308 |
| AMEX60DDU001005577 | AMEX60DDU001005577 |
| AMEX60DDU001027263 | UY3_00202[nr] |
| AMEX60DD018185 | AMEX60DD018185 |
| AMEX60DDU001015291 | AMEX60DDU001015291 |
| AMEX60DD047195 | VPS26C |
| AMEX60DD020161 | LOC107106186[nr] |
| AMEX60DDU001024207 | LOC115370421[nr] |
| AMEX60DD023459 | LOC112958752[nr]\|NTN4[hs] |
| AMEX60DD033026 | AMEX60DD033026 |
| AMEX60DD051055 | AMEX60DD051055 |
| AMEX60DDU001007620 | LOC109111278[nr] |
| AMEX60DDU001024490 | AMEX60DDU001024490 |
| AMEX60DDU001021428 | AMEX60DDU001021428 |
| AMEX60DDU001011744 | AMEX60DDU001011744 |
| AMEX60DD018047 | GRIK5 |
| AMEX60DDU001003784 | LOC104487650[nr]\|COG5[hs] |
| AMEX60DDU001026299 | LOC108785065[nr] |
| AMEX60DD039646 | LOC112543511[nr] |
| AMEX60DDU001007059 | LOC102461666[nr] |
| AMEX60DDU001024458 | LOC112543511[nr] |
| AMEX60DDU001028263 | LOC102361187[nr] |
| AMEX60DD009063 | CNTN2 |
| AMEX60DDU001028801 | AMEX60DDU001028801 |
| AMEX60DD028351 | CDIPT |
| AMEX60DDU001014985 | AMEX60DDU001014985 |
| AMEX60DD025603 | RENBP |
| AMEX60DD023032 | PRDM9 |
| AMEX60DDU001023627 | AMEX60DDU001023627 |
| AMEX60DDU001006201 | AMEX60DDU001006201 |
| AMEX60DDU001023275 | AMEX60DDU001023275 |
| AMEX60DDU001001871 | LOC112545447[nr] |
| AMEX60DD055828 | AMEX60DD055828 |
| AMEX60DD000284 | N/A |
| AMEX60DD014475 | AMEX60DD014475 |
| AMEX60DD045528 | CLOCK |
| AMEX60DD023065 | PRDM7[nr]\|ZNF300[hs] |
| AMEX60DD024784 | ZNF484 |
| AMEX60DDU001003660 | AMEX60DDU001003660 |
| AMEX60DDU001013750 | XELAEV_18030573MG[nr] |
| AMEX60DD012288 | TCTN3 |

| | |
|---|---|
| AMEX60DDU001038477 | LOC102444972[nr] |
| AMEX60DDU001004334 | LOC111559199[nr] |
| AMEX60DD031991 | LOC115080746[nr]\|TLCD4[hs] |
| AMEX60DD052899 | POLL |
| AMEX60DD013559 | LOC112547415[nr] |
| AMEX60DD031394 | CBX4 |
| AMEX60DD033346 | TRAPPC12 |
| AMEX60DD007846 | AMEX60DD007846 |
| AMEX60DDU001020029 | AMEX60DDU001020029 |
| AMEX60DD031832 | AMEX60DD031832 |
| AMEX60DD038867 | AMEX60DD038867 |
| AMEX60DD039568 | AMEX60DD039568 |
| AMEX60DD049583 | AMEX60DD049583 |
| AMEX60DDU001013127 | AMEX60DDU001013127 |
| AMEX60DD010223 | TBKBP1 |
| AMEX60DD035749 | AMEX60DD035749 |
| AMEX60DD009931 | MPP2 |
| AMEX60DDU001021999 | AMEX60DDU001021999 |
| AMEX60DD001566 | UY3_13470[nr] |
| AMEX60DDU001029259 | AMEX60DDU001029259 |
| AMEX60DDU001003924 | LOC108697669[nr] |
| AMEX60DD046352 | AMEX60DD046352 |
| AMEX60DD044318 | AMEX60DD044318 |
| AMEX60DDU001002309 | TUT7 |
| AMEX60DDU001001293 | AMEX60DDU001001293 |
| AMEX60DD024585 | AMEX60DD024585 |
| AMEX60DD017987 | LOC115475535[nr] |
| AMEX60DDU001021914 | LOC112545658[nr] |
| AMEX60DDU001025685 | E1301_TTI005140[nr] |
| AMEX60DDU001002511 | AMEX60DDU001002511 |
| AMEX60DD031635 | NOTCH3 |
| AMEX60DDU001034908 | LOC108700528[nr]\|RTL1[hs] |
| AMEX60DD012862 | AMEX60DD012862 |
| AMEX60DD013026 | AMEX60DD013026 |
| AMEX60DDU001007895 | UY3_09717[nr] |
| AMEX60DD014539 | AMEX60DD014539 |
| AMEX60DDU001038224 | AMEX60DDU001038224 |
| AMEX60DD017947 | AMEX60DD017947 |
| AMEX60DDU001021927 | PARPI_0014716[nr] |
| AMEX60DDU001036508 | LOC102461666[nr] |
| AMEX60DDU001021885 | AMEX60DDU001021885 |
| AMEX60DD046438 | AMEX60DD046438 |
| AMEX60DD034615 | VIT |
| AMEX60DD005192 | AMEX60DD005192 |
| AMEX60DD029987 | TEX49 |

| | |
|---|---|
| AMEX60DDU001022477 | AMEX60DDU001022477 |
| AMEX60DDU001026737 | AMEX60DDU001026737 |
| AMEX60DDU001038153 | AMEX60DDU001038153 |
| AMEX60DDU001022455 | AMEX60DDU001022455 |
| AMEX60DD023737 | CCDC66 |
| AMEX60DDU001025434 | AMEX60DDU001025434 |
| AMEX60DDU001006007 | LOC106524420[nr] |
| AMEX60DD012513 | LOC115473999[nr] |
| AMEX60DD001661 | LOC109062171[nr]\|AQP11[hs] |
| AMEX60DDU001015999 | LOC112545658[nr] |
| AMEX60DDU001016729 | AMEX60DDU001016729 |
| AMEX60DDU001004631 | AMEX60DDU001004631 |
| AMEX60DDU001024157 | AMEX60DDU001024157 |
| AMEX60DD004910 | IMMP1L |
| AMEX60DD018569 | AMEX60DD018569 |
| AMEX60DD022256 | CALCR |
| AMEX60DDU001009731 | AMEX60DDU001009731 |
| AMEX60DDU001036492 | LOC104942223[nr] |
| AMEX60DD053284 | AMEX60DD053284 |
| AMEX60DDU001019974 | AMEX60DDU001019974 |
| AMEX60DDU001027727 | AMEX60DDU001027727 |
| AMEX60DDU001008160 | AMEX60DDU001008160 |
| AMEX60DDU001016221 | AMEX60DDU001016221 |
| AMEX60DDU001037982 | AMEX60DDU001037982 |
| AMEX60DDU001023039 | AMEX60DDU001023039 |
| AMEX60DDU001002835 | LOC105908388[nr] |
| AMEX60DDU001037696 | AMEX60DDU001037696 |
| AMEX60DDU001012334 | AMEX60DDU001012334 |
| AMEX60DD026695 | LOC114021150[nr] |
| AMEX60DD032271 | ZNF180[nr]\|ZNF84[hs] |
| AMEX60DDU001033391 | AMEX60DDU001033391 |
| AMEX60DD006015 | SMAP2 |
| AMEX60DD028532 | AMEX60DD028532 |
| AMEX60DD046287 | SFXN5 |
| AMEX60DD054272 | LOC113408419[nr] |
| AMEX60DD055434 | AAES_19094[nr]\|UBE2F[hs] |
| AMEX60DDU001026336 | AMEX60DDU001026336 |
| AMEX60DDU001041600 | AMEX60DDU001041600 |
| AMEX60DDU001035663 | AMEX60DDU001035663 |
| AMEX60DD044955 | ELMOD2 |
| AMEX60DDU001024075 | AMEX60DDU001024075 |
| AMEX60DD008833 | SIKE1 |
| AMEX60DDU001027109 | AMEX60DDU001027109 |
| AMEX60DD015027 | DENND4B |
| AMEX60DD045044 | RPS3A |

| | |
|---|---|
| AMEX60DD024114 | AMEX60DD024114 |
| AMEX60DDU001018901 | POL[nr]\|HCG_1642748[hs] |
| AMEX60DDU001019630 | PARPI_0033309[nr] |
| AMEX60DD041760 | AMEX60DD041760 |
| AMEX60DD022924 | AMEX60DD022924 |
| AMEX60DD055978 | LOC107984745[hs] |
| AMEX60DDU001024306 | AMEX60DDU001024306 |
| AMEX60DDU001011617 | AMEX60DDU001011617 |
| AMEX60DDU001025620 | AMEX60DDU001025620 |
| AMEX60DDU001036381 | AMEX60DDU001036381 |
| AMEX60DDU001021230 | AMEX60DDU001021230 |
| AMEX60DDU001006087 | AMEX60DDU001006087 |
| AMEX60DDU001000718 | AMEX60DDU001000718 |
| AMEX60DDU001032000 | LOC112547415[nr] |
| AMEX60DDU001007092 | USP16 |
| AMEX60DDU001036461 | AMEX60DDU001036461 |
| AMEX60DD054735 | AKAP10 |
| AMEX60DD001639 | AMEX60DD001639 |
| AMEX60DDU001005787 | LOC106098505[nr]\|LOC100130764[hs] |
| AMEX60DDU001014351 | AMEX60DDU001014351 |
| AMEX60DDU001034015 | LOC102461666[nr] |
| AMEX60DD046710 | D9C73_028471[nr] |
| AMEX60DDU001014495 | LOC112545447[nr] |
| AMEX60DDU001031955 | AMEX60DDU001031955 |
| AMEX60DD031766 | AMEX60DD031766 |
| AMEX60DDU001007932 | LOC115388170[nr] |
| AMEX60DDU001005264 | APPL1 |
| AMEX60DDU001020688 | AMEX60DDU001020688 |
| AMEX60DD035933 | AMEX60DD035933 |
| AMEX60DD029232 | MIEF1 |
| AMEX60DDU001025442 | AMEX60DDU001025442 |
| AMEX60DDU001028354 | AMEX60DDU001028354 |
| AMEX60DDU001029630 | ERVK-19[nr] |
| AMEX60DDU001018558 | AMEX60DDU001018558 |
| AMEX60DDU001018820 | AMEX60DDU001018820 |
| AMEX60DD025198 | LOC114100016[nr]\|PLAAT3[hs] |
| AMEX60DDU001002816 | AMEX60DDU001002816 |
| AMEX60DDU001040550 | AMEX60DDU001040550 |
| AMEX60DDU001034661 | AMEX60DDU001034661 |
| AMEX60DDU001031274 | LOC114455105[nr] |
| AMEX60DDU001019112 | LOC112547415[nr] |
| AMEX60DD002257 | UBXN7 |
| AMEX60DDU001024299 | AMEX60DDU001024299 |
| AMEX60DD050058 | ILK |
| AMEX60DDU001007415 | AMEX60DDU001007415 |

| | |
|---|---|
| AMEX60DDU001023414 | AMEX60DDU001023414 |
| AMEX60DDU001031395 | AMEX60DDU001031395 |
| AMEX60DDU001015862 | AMEX60DDU001015862 |
| AMEX60DDU001020415 | LOC112432775[nr] |
| AMEX60DDU001001988 | AMEX60DDU001001988 |
| AMEX60DDU001010983 | LOC113074342[nr] |
| AMEX60DD049519 | AMEX60DD049519 |
| AMEX60DDU001026202 | AMEX60DDU001026202 |
| AMEX60DD054299 | RABGEF1 |
| AMEX60DDU001037001 | AMEX60DDU001037001 |
| AMEX60DD005541 | NEWT[nr]\|ID3[hs] |
| AMEX60DDU001038494 | LOC114595149[nr] |
| AMEX60DDU001017962 | AMEX60DDU001017962 |
| AMEX60DDU001014762 | UY3_08926[nr] |
| AMEX60DDU001009652 | LOC115090287[nr] |
| AMEX60DDU001016796 | AMEX60DDU001016796 |
| AMEX60DDU001022092 | AMEX60DDU001022092 |
| AMEX60DDU001017368 | AMEX60DDU001017368 |
| AMEX60DDU001031715 | FD755_019491[nr]\|LOC340211[hs] |
| AMEX60DDU001003956 | LOC112547415[nr] |
| AMEX60DD010086 | AMEX60DD010086 |
| AMEX60DD027162 | ASZ78_005489[nr]\|NRSN2[hs] |
| AMEX60DD048904 | TDRD3 |
| AMEX60DDU001004826 | AMEX60DDU001004826 |
| AMEX60DD006333 | ANKRD26 |
| AMEX60DD022617 | COL6A6 |
| AMEX60DD018598 | LAMC1 |
| AMEX60DDU001029162 | AMEX60DDU001029162 |
| AMEX60DDU001018668 | AMEX60DDU001018668 |
| AMEX60DDU001023446 | AMEX60DDU001023446 |
| AMEX60DD013281 | AMEX60DD013281 |
| AMEX60DDU001002052 | LOC108703992[nr] |
| AMEX60DDU001026944 | AMEX60DDU001026944 |
| AMEX60DDU001024412 | AMEX60DDU001024412 |
| AMEX60DDU001021519 | AMEX60DDU001021519 |
| AMEX60DDU001005490 | AMEX60DDU001005490 |
| AMEX60DD033344 | RNASEH1.S[nr]\|RNASEH1[hs] |
| AMEX60DDU001026618 | AMEX60DDU001026618 |
| AMEX60DD009882 | GPATCH8 |
| AMEX60DD034672 | LOC115094349[nr]\|ZNF717[hs] |
| AMEX60DDU001015843 | AMEX60DDU001015843 |
| AMEX60DD036516 | SLC35B2 |
| AMEX60DD017095 | AMEX60DD017095 |
| AMEX60DDU001022323 | AMEX60DDU001022323 |
| AMEX60DD029266 | LOC115084851[nr]\|FAM20C[hs] |

| | |
|---|---|
| AMEX60DDU001018892 | AMEX60DDU001018892 |
| AMEX60DDU001026831 | AMEX60DDU001026831 |
| AMEX60DD002872 | CGPICR_017125[nr]\|ANK1[hs] |
| AMEX60DDU001037489 | AMEX60DDU001037489 |
| AMEX60DD010884 | LOC107708190[nr]\|ABCB9[hs] |
| AMEX60DD037080 | ATRX |
| AMEX60DD039524 | IMPACT |
| AMEX60DDU001012837 | AMEX60DDU001012837 |
| AMEX60DD023851 | FAM107A |
| AMEX60DDU001021852 | LOC115182951[nr] |
| AMEX60DDU001018319 | AMEX60DDU001018319 |
| AMEX60DDU001024391 | LOC101944505[nr] |
| AMEX60DD002502 | DUSP26 |
| AMEX60DDU001024625 | AMEX60DDU001024625 |
| AMEX60DD036688 | AMEX60DD036688 |
| AMEX60DDU001017193 | AMEX60DDU001017193 |
| AMEX60DDU001019044 | AMEX60DDU001019044 |
| AMEX60DD008620 | PPP1R12B |
| AMEX60DDU001039499 | LOC115384260[nr] |
| AMEX60DDU001037413 | AMEX60DDU001037413 |
| AMEX60DDU001002798 | LOC116219103[nr] |
| AMEX60DDU001020569 | AMEX60DDU001020569 |
| AMEX60DD014364 | DOHH |
| AMEX60DD033121 | AMEX60DD033121 |
| AMEX60DD045107 | AMEX60DD045107 |
| AMEX60DD002552 | AB205_0008660[nr]\|ATP5MC3[hs] |
| AMEX60DD010861 | AMEX60DD010861 |
| AMEX60DDU001006514 | AMEX60DDU001006514 |
| AMEX60DD049162 | AMEX60DD049162 |
| AMEX60DDU001015817 | AMEX60DDU001015817 |
| AMEX60DD040272 | AMEX60DD040272 |
| AMEX60DD046657 | LOXL3 |
| AMEX60DD050038 | LOC115833775[nr]\|TRPM2[hs] |
| AMEX60DD035921 | AMEX60DD035921 |
| AMEX60DDU001030403 | AMEX60DDU001030403 |
| AMEX60DD006912 | FBXL14 |
| AMEX60DD021297 | AMEX60DD021297 |
| AMEX60DDU001001551 | AMEX60DDU001001551 |
| AMEX60DDU001003085 | PARPI_0009705[nr] |
| AMEX60DDU001018991 | AMEX60DDU001018991 |
| AMEX60DDU001026429 | LOC108700528[nr] |
| AMEX60DDU001001047 | AMEX60DDU001001047 |
| AMEX60DDU001018210 | AMEX60DDU001018210 |
| AMEX60DD011367 | AMEX60DD011367 |
| AMEX60DD009105 | OPTC |

| | |
|---|---|
| AMEX60DDU001019192 | LOC112543511[nr] |
| AMEX60DD043602 | LOC115271543[nr] |
| AMEX60DD022456 | AMEX60DD022456 |
| AMEX60DD004215 | FBXO22 |
| AMEX60DD003918 | AMEX60DD003918 |
| AMEX60DDU001024115 | LOC115466189[nr] |
| AMEX60DD031755 | LOC102931869[nr]\|SAMD1[hs] |
| AMEX60DD046936 | LOC113746826[nr] |
| AMEX60DD040428 | ZHX1 |
| AMEX60DDU001015743 | AMEX60DDU001015743 |
| AMEX60DD017399 | AMEX60DD017399 |
| AMEX60DDU001030109 | LOC115090287[nr] |
| AMEX60DD008778 | DEF6 |
| AMEX60DDU001020686 | LOC115815443[nr] |
| AMEX60DD044937 | AMEX60DD044937 |
| AMEX60DD046368 | AMEX60DD046368 |
| AMEX60DDU001037317 | AMEX60DDU001037317 |
| AMEX60DD030518 | WBP11 |
| AMEX60DD012434 | LOC112967127[nr]\|ZNF347[hs] |
| AMEX60DDU001038479 | AMEX60DDU001038479 |
| AMEX60DDU001019996 | N/A |
| AMEX60DD055695 | SP3 |
| AMEX60DD043682 | SCARB2 |
| AMEX60DD021824 | AMEX60DD021824 |
| AMEX60DDU001035332 | AMEX60DDU001035332 |
| AMEX60DDU001030124 | LOC108696536[nr] |
| AMEX60DDU001002460 | DPX16_22896[nr] |
| AMEX60DDU001012569 | AMEX60DDU001012569 |
| AMEX60DD037055 | SLC16A2 |
| AMEX60DDU001037879 | LOC115456987[nr]\|HSA6077[hs] |
| AMEX60DDU001019440 | AMEX60DDU001019440 |
| AMEX60DDU001036432 | ADD1 |
| AMEX60DDU001038861 | AMEX60DDU001038861 |
| AMEX60DDU001007616 | AMEX60DDU001007616 |
| AMEX60DD000160 | ARVCF |
| AMEX60DDU001007272 | AMEX60DDU001007272 |
| AMEX60DDU001028767 | AMEX60DDU001028767 |
| AMEX60DDU001040048 | LOC109200410[nr] |
| AMEX60DD056024 | RPS7.S[nr]\|RPS7[hs] |
| AMEX60DDU001001248 | AMEX60DDU001001248 |
| AMEX60DDU001006079 | XELAEV_18035126MG[nr] |
| AMEX60DDU001011605 | AMEX60DDU001011605 |
| AMEX60DD047269 | MRPS6.S[nr]\|MRPS6[hs] |
| AMEX60DDU001006704 | D9C73_028124[nr] |
| AMEX60DD002246 | PPP1R7 |

| | |
| --- | --- |
| AMEX60DD056486 | LOC115080640[nr]\|ZNF662[hs] |
| AMEX60DDU001041525 | AMEX60DDU001041525 |
| AMEX60DDU001039189 | PHYPO_G00144010[nr] |
| AMEX60DD010369 | N/A |
| AMEX60DD002333 | AMEX60DD002333 |
| AMEX60DD005150 | AMEX60DD005150 |
| AMEX60DD028983 | SMAD5 |
| AMEX60DDU001003115 | AMEX60DDU001003115 |
| AMEX60DD043372 | AMEX60DD043372 |
| AMEX60DD016931 | KCNJ10 |
| AMEX60DDU001014941 | AMEX60DDU001014941 |
| AMEX60DDU001035738 | AMEX60DDU001035738 |
| AMEX60DDU001001780 | EOD39_2888[nr] |
| AMEX60DDU001003522 | AMEX60DDU001003522 |
| AMEX60DD056064 | LOC106098505[nr] |
| AMEX60DDU001024836 | AMEX60DDU001024836 |
| AMEX60DDU001035695 | LOC111606787[nr]\|ENV[hs] |
| AMEX60DD023235 | CIDEC |
| AMEX60DDU001025034 | AMEX60DDU001025034 |
| AMEX60DD009564 | PSME2 |
| AMEX60DDU001005990 | RPUSD1.L[nr] |
| AMEX60DDU001009240 | AMEX60DDU001009240 |
| AMEX60DDU001024379 | AMEX60DDU001024379 |
| AMEX60DD035660 | PSME4 |
| AMEX60DDU001013162 | AMEX60DDU001013162 |
| AMEX60DD022677 | AMEX60DD022677 |
| AMEX60DDU001007716 | LOC100135188[nr] |
| AMEX60DDU001003290 | AB205_0205320[nr] |
| AMEX60DD043790 | AMEX60DD043790 |
| AMEX60DDU001030200 | AMEX60DDU001030200 |
| AMEX60DDU001042015 | AMEX60DDU001042015 |
| AMEX60DDU001001040 | AMEX60DDU001001040 |
| AMEX60DDU001001613 | AMEX60DDU001001613 |
| AMEX60DDU001019557 | LOC112432775[nr] |
| AMEX60DDU001015875 | AMEX60DDU001015875 |
| AMEX60DD008266 | SNRPF |
| AMEX60DDU001003084 | AMEX60DDU001003084 |
| AMEX60DDU001030888 | AMEX60DDU001030888 |
| AMEX60DD035493 | AMEX60DD035493 |
| AMEX60DD035494 | AMEX60DD035494 |
| AMEX60DD047934 | ZRSR2 |
| AMEX60DDU001033365 | AMEX60DDU001033365 |
| AMEX60DDU001010346 | AMEX60DDU001010346 |
| AMEX60DDU001015107 | ARHGAP22 |
| AMEX60DDU001037967 | BTBD2 |

| | |
| --- | --- |
| AMEX60DD044022 | RAP1GDS1 |
| AMEX60DDU001028844 | LOC115653627[nr] |
| AMEX60DDU001012479 | AMEX60DDU001012479 |
| AMEX60DDU001030673 | AMEX60DDU001030673 |
| AMEX60DD011867 | CCDC175[nr] |
| AMEX60DD035830 | SNRPB2 |
| AMEX60DD045015 | TMEM184C |
| AMEX60DDU001021370 | AMEX60DDU001021370 |
| AMEX60DDU001010868 | LOC115134013[nr] |
| AMEX60DD020655 | AMEX60DD020655 |
| AMEX60DDU001022430 | AMEX60DDU001022430 |
| AMEX60DDU001006073 | AMEX60DDU001006073 |
| AMEX60DD005496 | L3MBTL3 |
| AMEX60DDU001034493 | AMEX60DDU001034493 |
| AMEX60DDU001020690 | AMEX60DDU001020690 |
| AMEX60DDU001012001 | LOC103305703[nr] |
| AMEX60DDU001034714 | LOC113037671[nr]\|ZSCAN23[hs] |
| AMEX60DDU001033729 | AMEX60DDU001033729 |
| AMEX60DDU001026051 | AMEX60DDU001026051 |
| AMEX60DD018567 | TPR |
| AMEX60DDU001012566 | AMEX60DDU001012566 |
| AMEX60DD050843 | COL27A1[nr]\|COL5A3[hs] |
| AMEX60DDU001041214 | AMEX60DDU001041214 |
| AMEX60DDU001016151 | AMEX60DDU001016151 |
| AMEX60DDU001019432 | AMEX60DDU001019432 |
| AMEX60DD028553 | NDRG3 |
| AMEX60DD025116 | AMEX60DD025116 |
| AMEX60DD031586 | LOC109916227[nr]\|KCTD1[hs] |
| AMEX60DDU001013605 | AMEX60DDU001013605 |
| AMEX60DDU001006074 | AMEX60DDU001006074 |
| AMEX60DD000135 | AMEX60DD000135 |
| AMEX60DDU001009718 | AMEX60DDU001009718 |
| AMEX60DDU001037729 | LOC114024758[nr] |
| AMEX60DD046733 | NPM1[nr] |
| AMEX60DDU001025693 | AMEX60DDU001025693 |
| AMEX60DD007261 | LOC112551963[nr]\|MAS1[hs] |
| AMEX60DD050216 | AMEX60DD050216 |
| AMEX60DD043943 | AMEX60DD043943 |
| AMEX60DD040456 | AMEX60DD040456 |
| AMEX60DDU001030183 | AMEX60DDU001030183 |
| AMEX60DDU001000948 | AMEX60DDU001000948 |
| AMEX60DDU001011958 | AMEX60DDU001011958 |
| AMEX60DD007220 | MPEG1 |
| AMEX60DDU001019747 | LOC112547415[nr] |
| AMEX60DDU001032350 | AMEX60DDU001032350 |

| | |
|---|---|
| AMEX60DDU001001455 | AMEX60DDU001001455 |
| AMEX60DD032340 | ZNF300[hs] |
| AMEX60DD006905 | NINJ2[nr]\|NINJ1[hs] |
| AMEX60DD007082 | NDUFB2 |
| AMEX60DDU001010067 | LOC112547415[nr] |
| AMEX60DDU001027482 | LOC108702251[nr] |
| AMEX60DDU001004173 | AMEX60DDU001004173 |
| AMEX60DD006442 | LOC115477400[nr]\|PNPLA2[hs] |
| AMEX60DD006887 | AMEX60DD006887 |
| AMEX60DDU001041465 | AMEX60DDU001041465 |
| AMEX60DD039797 | ASPH |
| AMEX60DDU001024251 | AMEX60DDU001024251 |
| AMEX60DDU001032455 | AMEX60DDU001032455 |
| AMEX60DDU001019773 | AMEX60DDU001019773 |
| AMEX60DD000948 | SF3A1 |
| AMEX60DD050563 | LOC112543511[nr] |
| AMEX60DD007862 | AMEX60DD007862 |
| AMEX60DD032211 | MAN2B1[nr] |
| AMEX60DDU001034150 | AMEX60DDU001034150 |
| AMEX60DD039698 | H355_013445[nr]\|RB1CC1[hs] |
| AMEX60DDU001002747 | LOC106731944[nr] |
| AMEX60DDU001033016 | AMEX60DDU001033016 |
| AMEX60DDU001034308 | AMEX60DDU001034308 |
| AMEX60DD004694 | USH1C |
| AMEX60DDU001030435 | LOC108703992[nr] |
| AMEX60DDU001008238 | AMEX60DDU001008238 |
| AMEX60DD029411 | LOC101931677[nr]\|ZNF570[hs] |
| AMEX60DDU001018024 | AMEX60DDU001018024 |
| AMEX60DD002464 | AMEX60DD002464 |
| AMEX60DD006427 | AMEX60DD006427 |
| AMEX60DD032410 | AMEX60DD032410 |
| AMEX60DD048431 | AMEX60DD048431 |
| AMEX60DDU001011788 | AMEX60DDU001011788 |
| AMEX60DDU001010417 | AMEX60DDU001010417 |
| AMEX60DD041829 | AMEX60DD041829 |
| AMEX60DD002739 | C3[nr]\|TIMP1[hs] |
| AMEX60DDU001013707 | AMEX60DDU001013707 |
| AMEX60DDU001009992 | AMEX60DDU001009992 |
| AMEX60DDU001026190 | AMEX60DDU001026190 |
| AMEX60DD041216 | AMEX60DD041216 |
| AMEX60DDU001016814 | AMEX60DDU001016814 |
| AMEX60DDU001015858 | AMEX60DDU001015858 |
| AMEX60DDU001022153 | LOC115075634[nr] |
| AMEX60DDU001003505 | AMEX60DDU001003505 |
| AMEX60DDU001023785 | LOC114569086[nr] |

| | |
|---|---|
| AMEX60DDU001008673 | AMEX60DDU001008673 |
| AMEX60DD036456 | AMEX60DD036456 |
| AMEX60DDU001021463 | AMEX60DDU001021463 |
| AMEX60DD034151 | FAM184A |
| AMEX60DD034910 | AMEX60DD034910 |
| AMEX60DD053195 | ABLIM1 |
| AMEX60DDU001020175 | AMEX60DDU001020175 |
| AMEX60DD029268 | AMEX60DD029268 |
| AMEX60DDU001004366 | AMEX60DDU001004366 |
| AMEX60DDU001005115 | LOC108794750[nr] |
| AMEX60DD001950 | HPS3 |
| AMEX60DD049364 | GJB2[nr]\|GJB6[hs] |
| AMEX60DD022310 | H355_012434[nr]\|SNX13[hs] |
| AMEX60DD018321 | CAMSAP2 |
| AMEX60DDU001001710 | AMEX60DDU001001710 |
| AMEX60DDU001011813 | AMEX60DDU001011813 |
| AMEX60DDU001031100 | AMEX60DDU001031100 |
| AMEX60DDU001025349 | AMEX60DDU001025349 |
| AMEX60DDU001006837 | AMEX60DDU001006837 |
| AMEX60DD029375 | ANKRD54 |
| AMEX60DDU001040859 | CCDC115 |
| AMEX60DD045968 | AMEX60DD045968 |
| AMEX60DD020272 | MGRN1 |
| AMEX60DD017582 | EOD39_21475[nr] |
| AMEX60DD022115 | RSU1 |
| AMEX60DD022216 | AKAP9 |
| AMEX60DDU001039666 | LOC108264069[nr]\|LOC105373926[hs] |
| AMEX60DD011480 | AMEX60DD011480 |
| AMEX60DDU001020526 | AMEX60DDU001020526 |
| AMEX60DD001928 | TSC22D2 |
| AMEX60DDU001027165 | AMEX60DDU001027165 |
| AMEX60DD024040 | AMEX60DD024040 |
| AMEX60DD023692 | CARD19 |
| AMEX60DDU001009702 | AMEX60DDU001009702 |
| AMEX60DD006321 | CAPZA2 |
| AMEX60DD037197 | DBR06_SOUSAS32310009[nr]\|XIAP[hs] |
| AMEX60DD023507 | LOC106598353[nr]\|CAND1[hs] |
| AMEX60DDU001009437 | LOC106702273[nr]\|ENV[hs] |
| AMEX60DDU001018689 | AMEX60DDU001018689 |
| AMEX60DDU001013252 | AMEX60DDU001013252 |
| AMEX60DD048092 | AMEX60DD048092 |
| AMEX60DDU001008870 | XELAEV_18036011MG[nr] |
| AMEX60DD014535 | AMEX60DD014535 |
| AMEX60DDU001011369 | LOC115581680[nr] |
| AMEX60DDU001039384 | AMEX60DDU001039384 |

| | |
| --- | --- |
| AMEX60DD000599 | CCDC62 |
| AMEX60DD017315 | AMEX60DD017315 |
| AMEX60DDU001009233 | VMD2[nr] |
| AMEX60DDU001012922 | AMEX60DDU001012922 |
| AMEX60DDU001037123 | AMEX60DDU001037123 |
| AMEX60DDU001018213 | AMEX60DDU001018213 |
| AMEX60DDU001031789 | AMEX60DDU001031789 |
| AMEX60DD045993 | ADD1 |
| AMEX60DDU001002983 | AMEX60DDU001002983 |
| AMEX60DDU001033135 | AMEX60DDU001033135 |
| AMEX60DDU001003537 | AMEX60DDU001003537 |
| AMEX60DD035950 | AMEX60DD035950 |
| AMEX60DD031764 | AMEX60DD031764 |
| AMEX60DD035832 | AMEX60DD035832 |
| AMEX60DD026141 | LOC103306367[nr] |
| AMEX60DDU001023047 | AMEX60DDU001023047 |
| AMEX60DD027384 | BCAS1 |
| AMEX60DDU001007356 | AMEX60DDU001007356 |
| AMEX60DDU001019662 | AMEX60DDU001019662 |
| AMEX60DDU001019801 | LOC114068537[nr]\|CACNA2D3[hs] |
| AMEX60DDU001007857 | AMEX60DDU001007857 |
| AMEX60DD016054 | AMEX60DD016054 |
| AMEX60DD016725 | AMEX60DD016725 |
| AMEX60DD016893 | AMEX60DD016893 |
| AMEX60DD017533 | AMEX60DD017533 |
| AMEX60DD035275 | IP6K3[nr] |
| AMEX60DDU001021921 | AMEX60DDU001021921 |
| AMEX60DD005049 | AMEX60DD005049 |
| AMEX60DD018372 | AMEX60DD018372 |
| AMEX60DDU001002076 | AMEX60DDU001002076 |
| AMEX60DD024622 | ESRRGR.L[nr] |
| AMEX60DD003580 | C1H15ORF40[nr]\|C15ORF40[hs] |
| AMEX60DD017385 | AMEX60DD017385 |
| AMEX60DD053196 | AMEX60DD053196 |
| AMEX60DDU001028451 | AMEX60DDU001028451 |
| AMEX60DD014815 | AMEX60DD014815 |
| AMEX60DD039640 | LOC110071128[nr] |
| AMEX60DD029326 | C1QTNF6[nr]\|C1QTNF1[hs] |
| AMEX60DD053921 | PCSK7 |
| AMEX60DDU001030917 | AMEX60DDU001030917 |
| AMEX60DD034104 | SERINC1[nr] |
| AMEX60DDU001037045 | AMEX60DDU001037045 |
| AMEX60DD055543 | SLC19A1 |
| AMEX60DDU001038847 | LOC115458815[nr] |
| AMEX60DDU001014332 | XELAEV_18013494MG[nr] |

| | |
|---|---|
| AMEX60DDU001018285 | AMEX60DDU001018285 |
| AMEX60DDU001015579 | LOC106527161[nr] |
| AMEX60DDU001022800 | AMEX60DDU001022800 |
| AMEX60DDU001019718 | AMEX60DDU001019718 |
| AMEX60DD014819 | AMEX60DD014819 |
| AMEX60DDU001039588 | AMEX60DDU001039588 |
| AMEX60DDU001008465 | LOC102461666[nr] |
| AMEX60DDU001017633 | AMEX60DDU001017633 |
| AMEX60DD037465 | FHL1 |
| AMEX60DDU001010726 | AMEX60DDU001010726 |
| AMEX60DDU001023861 | AMEX60DDU001023861 |
| AMEX60DDU001031928 | AMEX60DDU001031928 |
| AMEX60DD046507 | INO80B |
| AMEX60DDU001030682 | AMEX60DDU001030682 |
| AMEX60DD003402 | AAGAB |
| AMEX60DD002178 | AMEX60DD002178 |
| AMEX60DDU001008717 | AMEX60DDU001008717 |
| AMEX60DD012631 | PARPI_0017951[nr]\|ENO3[hs] |
| AMEX60DDU001041801 | AMEX60DDU001041801 |
| AMEX60DDU001018526 | AMEX60DDU001018526 |
| AMEX60DDU001000875 | AMEX60DDU001000875 |
| AMEX60DDU001003644 | LOC115395558[nr] |
| AMEX60DD042259 | LOC106593872[nr] |
| AMEX60DD032139 | CC2D1A |
| AMEX60DD027661 | AMEX60DD027661 |
| AMEX60DD050704 | MRPS2 |
| AMEX60DD013013 | KDM6B[nr] |
| AMEX60DD049584 | AMEX60DD049584 |
| AMEX60DD033371 | SH3YL1[nr]\|ALKAL2[hs] |
| AMEX60DD015877 | AMEX60DD015877 |
| AMEX60DDU001033316 | XELAEV_18035126MG[nr] |
| AMEX60DDU001019719 | LOC106702742[nr] |
| AMEX60DDU001007338 | PIP4P1 |
| AMEX60DD046168 | CTNNA2 |
| AMEX60DD040589 | ROHU_007132[nr] |
| AMEX60DD004891 | AMEX60DD004891 |
| AMEX60DDU001014579 | AMEX60DDU001014579 |
| AMEX60DD055662 | LOC105357518[nr]\|CYBRD1[hs] |
| AMEX60DD037701 | LOC111928545[nr]\|DIAPH2[hs] |
| AMEX60DDU001020388 | LOC112545658[nr] |
| AMEX60DDU001007202 | AMEX60DDU001007202 |
| AMEX60DD034896 | GSONMT00076748001[nr]\|PACRG[hs] |
| AMEX60DDU001008518 | AMEX60DDU001008518 |
| AMEX60DD000735 | ISCU |
| AMEX60DDU001026280 | AMEX60DDU001026280 |

| | |
|---|---|
| AMEX60DDU001018245 | AMEX60DDU001018245 |
| AMEX60DDU001023606 | AMEX60DDU001023606 |
| AMEX60DD043656 | THEX1[nr]\|ERI1[hs] |
| AMEX60DDU001037533 | AMEX60DDU001037533 |
| AMEX60DDU001001999 | AMEX60DDU001001999 |
| AMEX60DDU001008734 | AMEX60DDU001008734 |
| AMEX60DD029192 | CCDC134 |
| AMEX60DD018312 | AMEX60DD018312 |
| AMEX60DD011787 | LOC105357518[nr] |
| AMEX60DDU001027819 | AMEX60DDU001027819 |
| AMEX60DDU001003487 | AMEX60DDU001003487 |
| AMEX60DDU001039010 | AMEX60DDU001039010 |
| AMEX60DDU001017958 | AMEX60DDU001017958 |
| AMEX60DDU001012913 | AMEX60DDU001012913 |
| AMEX60DD037249 | SLC25A43 |
| AMEX60DDU001014584 | AMEX60DDU001014584 |
| AMEX60DDU001009287 | AMEX60DDU001009287 |
| AMEX60DD051816 | NRBF2 |
| AMEX60DD016178 | COX6B1.L[nr]\|COX6B1[hs] |
| AMEX60DDU001005986 | LOC112547415[nr] |
| AMEX60DDU001005658 | AMEX60DDU001005658 |
| AMEX60DDU001016847 | AMEX60DDU001016847 |
| AMEX60DDU001037033 | AMEX60DDU001037033 |
| AMEX60DDU001030216 | N/A |
| AMEX60DD002150 | MFF |
| AMEX60DD027725 | ABLIM3 |
| AMEX60DD041956 | CAND1[nr] |
| AMEX60DDU001041929 | AMEX60DDU001041929 |
| AMEX60DD040876 | PRDM9 |
| AMEX60DDU001011111 | AMEX60DDU001011111 |
| AMEX60DDU001008196 | LOC111606787[nr] |
| AMEX60DDU001017446 | AMEX60DDU001017446 |
| AMEX60DD034556 | C3H6ORF120[nr]\|C6ORF120[hs] |
| AMEX60DDU001019429 | AMEX60DDU001019429 |
| AMEX60DDU001023743 | AMEX60DDU001023743 |
| AMEX60DDU001029369 | AMEX60DDU001029369 |
| AMEX60DDU001002150 | DNTS_016476[nr] |
| AMEX60DD053205 | GFRA1 |
| AMEX60DD041881 | DNAJC21 |
| AMEX60DDU001041840 | DPX16_9931[nr] |
| AMEX60DD026783 | AMEX60DD026783 |
| AMEX60DD043581 | ARL9[nr] |
| AMEX60DD039237 | ZNF516 |
| AMEX60DDU001001076 | AMEX60DDU001001076 |
| AMEX60DDU001023460 | AMEX60DDU001023460 |

| | |
|---|---|
| AMEX60DDU001012409 | AMEX60DDU001012409 |
| AMEX60DDU001030180 | AMEX60DDU001030180 |
| AMEX60DDU001000320 | AMEX60DDU001000320 |
| AMEX60DDU001028322 | AMEX60DDU001028322 |
| AMEX60DDU001038942 | AMEX60DDU001038942 |
| AMEX60DD034470 | LOC101955705[nr] |
| AMEX60DD044107 | LOC115653972[nr]\|CRIP2[hs] |
| AMEX60DD030096 | SPARC |
| AMEX60DDU001015941 | AMEX60DDU001015941 |
| AMEX60DDU001033287 | AMEX60DDU001033287 |
| AMEX60DDU001002358 | AMEX60DDU001002358 |
| AMEX60DDU001030598 | AMEX60DDU001030598 |
| AMEX60DD020019 | AMEX60DD020019 |
| AMEX60DD031232 | AMEX60DD031232 |
| AMEX60DDU001028062 | AMEX60DDU001028062 |
| AMEX60DD052031 | LOC108786602[nr]\|RAP1GDS1[hs] |
| AMEX60DDU001034003 | AMEX60DDU001034003 |
| AMEX60DDU001036997 | AMEX60DDU001036997 |
| AMEX60DD052694 | PWWP2B |
| AMEX60DD040832 | CFAP20 |
| AMEX60DDU001033907 | AMEX60DDU001033907 |
| AMEX60DDU001022125 | AMEX60DDU001022125 |
| AMEX60DD045403 | UFSP2 |
| AMEX60DDU001031233 | AMEX60DDU001031233 |
| AMEX60DDU001024645 | HGFAC[nr] |
| AMEX60DD049695 | AMEX60DD049695 |
| AMEX60DDU001032341 | LOC112432775[nr] |
| AMEX60DD002677 | UGGT1 |
| AMEX60DDU001004932 | AMEX60DDU001004932 |
| AMEX60DDU001011317 | LOC115646540[nr] |
| AMEX60DDU001032383 | LOC115084588[nr] |
| AMEX60DDU001032768 | AMEX60DDU001032768 |
| AMEX60DD041213 | AMEX60DD041213 |
| AMEX60DDU001009109 | AMEX60DDU001009109 |
| AMEX60DD002985 | NEFL |
| AMEX60DDU001018893 | OPN5 |
| AMEX60DD038352 | SLC22A23 |
| AMEX60DDU001008035 | AMEX60DDU001008035 |
| AMEX60DDU001031713 | AMEX60DDU001031713 |
| AMEX60DD015575 | AMEX60DD015575 |
| AMEX60DDU001015378 | AMEX60DDU001015378 |
| AMEX60DD038909 | LOC112983031[nr]\|PCBP3[hs] |
| AMEX60DDU001041436 | LOC112545658[nr] |
| AMEX60DDU001012491 | AMEX60DDU001012491 |
| AMEX60DDU001042192 | GSONMT00045911001[nr]\|NAG13[hs] |

| | |
| --- | --- |
| AMEX60DDU001034965 | AMEX60DDU001034965 |
| AMEX60DDU001028433 | ELOVL5.L[nr]\|ELOVL5[hs] |
| AMEX60DD024909 | AMEX60DD024909 |
| AMEX60DD026926 | SUN3[nr] |
| AMEX60DDU001005305 | AMEX60DDU001005305 |
| AMEX60DDU001035474 | AMEX60DDU001035474 |
| AMEX60DDU001003917 | AMEX60DDU001003917 |
| AMEX60DD014424 | LOC104486715[nr]\|REXO1[hs] |
| AMEX60DD007469 | LOC102745241[nr]\|COG5[hs] |
| AMEX60DDU001024211 | LOC112543511[nr] |
| AMEX60DD045463 | VPS37A |
| AMEX60DDU001016733 | LOC102461666[nr] |
| AMEX60DDU001033304 | AMEX60DDU001033304 |
| AMEX60DDU001030445 | AMEX60DDU001030445 |
| AMEX60DDU001025637 | AMEX60DDU001025637 |
| AMEX60DDU001032824 | AMEX60DDU001032824 |
| AMEX60DD031725 | AMEX60DD031725 |
| AMEX60DDU001034110 | ROHU_026682[nr] |
| AMEX60DD004404 | AMEX60DD004404 |
| AMEX60DD047384 | AMEX60DD047384 |
| AMEX60DD037120 | AMEX60DD037120 |
| AMEX60DDU001011140 | AMEX60DDU001011140 |
| AMEX60DD051175 | PIK3CD[nr] |
| AMEX60DDU001028214 | NDUFAF2 |
| AMEX60DDU001011945 | AMEX60DDU001011945 |
| AMEX60DDU001026338 | ARHGEF5 |
| AMEX60DD000570 | EIF2B1 |
| AMEX60DD005247 | CRY2 |
| AMEX60DDU001026191 | LOC115474067[nr] |
| AMEX60DDU001026738 | AMEX60DDU001026738 |
| AMEX60DDU001012037 | LOC104633424[nr]\|THUMPD2[hs] |
| AMEX60DD047993 | CCDC138 |
| AMEX60DDU001028208 | AMEX60DDU001028208 |
| AMEX60DD032443 | LOC107523802[nr]\|ZNF282[hs] |
| AMEX60DD050793 | BRINP1 |
| AMEX60DDU001015363 | LOC107685937[nr] |
| AMEX60DDU001030209 | AMEX60DDU001030209 |
| AMEX60DD029489 | AMEX60DD029489 |
| AMEX60DDU001002561 | AMEX60DDU001002561 |
| AMEX60DD035419 | AMEX60DD035419 |
| AMEX60DDU001001681 | AMEX60DDU001001681 |
| AMEX60DDU001025181 | LOC114481864[nr] |
| AMEX60DDU001010331 | AMEX60DDU001010331 |
| AMEX60DD017119 | PIEZO1 |
| AMEX60DDU001002234 | AMEX60DDU001002234 |

| | |
|---|---|
| AMEX60DDU001040708 | LOC568735[nr] |
| AMEX60DD034065 | LOC103275911[nr] |
| AMEX60DDU001037844 | AMEX60DDU001037844 |
| AMEX60DDU001004801 | AMEX60DDU001004801 |
| AMEX60DD050319 | AMEX60DD050319 |
| AMEX60DDU001028319 | AB205_0055180[nr] |
| AMEX60DD053147 | VTI1A |
| AMEX60DDU001016510 | LOC108698892[nr] |
| AMEX60DDU001025532 | AMEX60DDU001025532 |
| AMEX60DD018428 | AMEX60DD018428 |
| AMEX60DDU001038540 | AMEX60DDU001038540 |
| AMEX60DD037639 | LOC102075523[nr] |
| AMEX60DDU001026031 | AMEX60DDU001026031 |
| AMEX60DDU001000505 | AMEX60DDU001000505 |
| AMEX60DDU001018692 | LOC109085450[nr] |
| AMEX60DDU001030329 | L1TD1[hs] |
| AMEX60DD013560 | GPX4.L[nr]\|GPX4[hs] |
| AMEX60DD040191 | COX6C[hs] |
| AMEX60DD036816 | MED12 |
| AMEX60DDU001004265 | AMEX60DDU001004265 |
| AMEX60DDU001018453 | AMEX60DDU001018453 |
| AMEX60DD014305 | AMEX60DD014305 |
| AMEX60DDU001012426 | LOC113745152[nr] |
| AMEX60DDU001000009 | AMEX60DDU001000009 |
| AMEX60DDU001036598 | AMEX60DDU001036598 |
| AMEX60DD031365 | DR999_PMT11427[nr]\|RNF213[hs] |
| AMEX60DD020905 | NDUFAB1 |
| AMEX60DD014632 | UY3_03252[nr]\|ZNF180[hs] |
| AMEX60DDU001018982 | TMEM231 |
| AMEX60DD035326 | AMEX60DD035326 |
| AMEX60DDU001038534 | AMEX60DDU001038534 |
| AMEX60DD036862 | LOC104150633[nr]\|PRSS23[hs] |
| AMEX60DDU001007461 | LOC107575093[nr] |
| AMEX60DD032915 | CDC5L |
| AMEX60DDU001010247 | AMEX60DDU001010247 |
| AMEX60DD013233 | AMEX60DD013233 |
| AMEX60DD019332 | AMEX60DD019332 |
| AMEX60DD045397 | AMEX60DD045397 |
| AMEX60DD015813 | AMEX60DD015813 |
| AMEX60DD054784 | LOC100130764 |
| AMEX60DDU001001158 | AMEX60DDU001001158 |
| AMEX60DDU001016859 | LOC102461666[nr] |
| AMEX60DDU001033140 | AMEX60DDU001033140 |
| AMEX60DDU001018768 | AMEX60DDU001018768 |
| AMEX60DDU001034828 | AMEX60DDU001034828 |

| | |
|---|---|
| AMEX60DDU001009075 | LOC109069697[nr] |
| AMEX60DD009709 | CDC27 |
| AMEX60DD041720 | SMAD2 |
| AMEX60DDU001038360 | AMEX60DDU001038360 |
| AMEX60DDU001031575 | CDR1[nr] |
| AMEX60DD004605 | FADS1[hs] |
| AMEX60DDU001000503 | HMGXB3 |
| AMEX60DD004389 | AMEX60DD004389 |
| AMEX60DDU001006249 | AMEX60DDU001006249 |
| AMEX60DD050290 | SPTAN1 |
| AMEX60DDU001015780 | AMEX60DDU001015780 |
| AMEX60DDU001023424 | AMEX60DDU001023424 |
| AMEX60DDU001034548 | AMEX60DDU001034548 |
| AMEX60DD019743 | XELAEV_18023133MG[nr]\|CYP4B1[hs] |
| AMEX60DDU001034574 | AMEX60DDU001034574 |
| AMEX60DDU001020250 | AMEX60DDU001020250 |
| AMEX60DD036828 | NLGN3 |
| AMEX60DD011030 | AMEX60DD011030 |
| AMEX60DDU001020679 | LOC114595149[nr] |
| AMEX60DD020112 | LOC114789635[nr]\|ZNF160[hs] |
| AMEX60DDU001031003 | AMEX60DDU001031003 |
| AMEX60DDU001025826 | AMEX60DDU001025826 |
| AMEX60DD039752 | DR999_PMT05384[nr] |
| AMEX60DDU001035186 | AMEX60DDU001035186 |
| AMEX60DDU001003012 | AMEX60DDU001003012 |
| AMEX60DDU001022000 | AMEX60DDU001022000 |
| AMEX60DD009675 | AMEX60DD009675 |
| AMEX60DDU001019451 | AMEX60DDU001019451 |
| AMEX60DD002176 | LOC104267876[nr] |
| AMEX60DDU001000512 | AMEX60DDU001000512 |
| AMEX60DDU001039774 | AMEX60DDU001039774 |
| AMEX60DDU001032348 | AMEX60DDU001032348 |
| AMEX60DD031333 | AMEX60DD031333 |
| AMEX60DD010765 | AMEX60DD010765 |
| AMEX60DDU001022867 | LOC114440735[nr] |
| AMEX60DDU001032187 | AMEX60DDU001032187 |
| AMEX60DDU001035011 | AMEX60DDU001035011 |
| AMEX60DDU001032987 | AMEX60DDU001032987 |
| AMEX60DDU001000787 | AMEX60DDU001000787 |
| AMEX60DD031046 | RAB11FIP4 |
| AMEX60DDU001004288 | AMEX60DDU001004288 |
| AMEX60DD011273 | RIN3 |
| AMEX60DDU001005064 | RTL1[hs] |
| AMEX60DD038673 | AMEX60DD038673 |
| AMEX60DDU001011588 | AMEX60DDU001011588 |

| | |
|---|---|
| AMEX60DDU001021331 | AMEX60DDU001021331 |
| AMEX60DDU001032398 | POL[nr]\|PEG10[hs] |
| AMEX60DD003391 | CRTC3[nr]\|CRTC1[hs] |
| AMEX60DD041772 | AMEX60DD041772 |
| AMEX60DDU001004268 | LOC112545447[nr] |
| AMEX60DD021336 | AMEX60DD021336 |
| AMEX60DDU001036882 | AMEX60DDU001036882 |
| AMEX60DDU001004345 | LOC116219103[nr] |
| AMEX60DDU001031099 | AMEX60DDU001031099 |
| AMEX60DD042365 | AMEX60DD042365 |
| AMEX60DDU001040459 | AMEX60DDU001040459 |
| AMEX60DD048521 | PRPS2 |
| AMEX60DDU001024194 | AMEX60DDU001024194 |
| AMEX60DDU001039633 | AMEX60DDU001039633 |
| AMEX60DD015281 | CLEC3A |
| AMEX60DDU001009261 | AMEX60DDU001009261 |
| AMEX60DDU001014892 | AMEX60DDU001014892 |
| AMEX60DD054731 | ALDH3A2 |
| AMEX60DDU001037258 | AMEX60DDU001037258 |
| AMEX60DDU001011789 | AMEX60DDU001011789 |
| AMEX60DDU001040584 | E1301_TTI005140[nr] |
| AMEX60DDU001009412 | AMEX60DDU001009412 |
| AMEX60DD026574 | AMEX60DD026574 |
| AMEX60DD040419 | DERL1 |
| AMEX60DD026793 | AMEX60DD026793 |
| AMEX60DDU001018151 | AMEX60DDU001018151 |
| AMEX60DD014140 | LOC115821001[nr]\|FKBP8[hs] |
| AMEX60DD021558 | SEC22C |
| AMEX60DD013594 | AMEX60DD013594 |
| AMEX60DDU001003904 | AMEX60DDU001003904 |
| AMEX60DDU001018085 | AMEX60DDU001018085 |
| AMEX60DDU001020367 | AMEX60DDU001020367 |
| AMEX60DD028501 | AMEX60DD028501 |
| AMEX60DDU001006844 | ROHU_014591[nr] |
| AMEX60DDU001023350 | AMEX60DDU001023350 |
| AMEX60DDU001040922 | AMEX60DDU001040922 |
| AMEX60DD013689 | TPGS1 |
| AMEX60DDU001038994 | AMEX60DDU001038994 |
| AMEX60DD042777 | PGGT1B |
| AMEX60DDU001018384 | E1301_TTI005140[nr] |
| AMEX60DD025384 | UQCC3[nr] |
| AMEX60DD049890 | WDR3[nr]\|LOC100130764[hs] |
| AMEX60DDU001033245 | AMEX60DDU001033245 |
| AMEX60DD028991 | SPOCK1 |
| AMEX60DD019149 | EVI5[nr]\|HCG21706[hs] |

| | |
|---|---|
| AMEX60DDU001038725 | AMEX60DDU001038725 |
| AMEX60DDU001037422 | AMEX60DDU001037422 |
| AMEX60DD035361 | HNRNPU |
| AMEX60DD051663 | AMEX60DD051663 |
| AMEX60DDU001033182 | AMEX60DDU001033182 |
| AMEX60DDU001022691 | AMEX60DDU001022691 |
| AMEX60DDU001005385 | LOC113138288[nr] |
| AMEX60DD036377 | GLO1[nr] |
| AMEX60DDU001029732 | DPX16_21124[nr] |
| AMEX60DD032830 | CTSB[nr] |
| AMEX60DDU001035849 | AMEX60DDU001035849 |
| AMEX60DD056035 | DBI |
| AMEX60DD056808 | LOC115181669[nr] |
| AMEX60DDU001036775 | AMEX60DDU001036775 |
| AMEX60DDU001035049 | AMEX60DDU001035049 |
| AMEX60DDU001031723 | AMEX60DDU001031723 |
| AMEX60DDU001014679 | LOC115088534[nr]\|HARBI1[hs] |
| AMEX60DDU001039654 | PARPI_0033309[nr] |
| AMEX60DDU001030237 | AMEX60DDU001030237 |
| AMEX60DD031065 | AMEX60DD031065 |
| AMEX60DDU001025836 | AMEX60DDU001025836 |
| AMEX60DDU001013581 | AMEX60DDU001013581 |
| AMEX60DD043746 | AMEX60DD043746 |
| AMEX60DD001378 | LOC112551351[nr] |
| AMEX60DDU001004103 | AMEX60DDU001004103 |
| AMEX60DD016689 | LOC115470833[nr] |
| AMEX60DD052480 | ANK3 |
| AMEX60DD046069 | AMEX60DD046069 |
| AMEX60DDU001033133 | LOC112551292[nr] |
| AMEX60DDU001032464 | NAP1L1.S[nr] |
| AMEX60DDU001033218 | D9C73_027967[nr] |
| AMEX60DD040413 | HAS2 |
| AMEX60DDU001016920 | AMEX60DDU001016920 |
| AMEX60DD027526 | LOC115096358[nr]\|TGM6[hs] |
| AMEX60DDU001021294 | AMEX60DDU001021294 |
| AMEX60DD038138 | AMEX60DD038138 |
| AMEX60DD006930 | ADA2 |
| AMEX60DD033200 | AMEX60DD033200 |
| AMEX60DDU001031279 | AMEX60DDU001031279 |
| AMEX60DDU001033519 | AMEX60DDU001033519 |
| AMEX60DDU001017702 | LOC115396492[nr] |
| AMEX60DD004785 | ZNF143 |
| AMEX60DDU001027211 | LOC100130764 |
| AMEX60DDU001039134 | AMEX60DDU001039134 |
| AMEX60DD024785 | LOC106571820[nr]\|PRDM9[hs] |

| | |
|---|---|
| AMEX60DDU001036024 | AMEX60DDU001036024 |
| AMEX60DDU001026400 | AMEX60DDU001026400 |
| AMEX60DD041925 | LOC104639736[nr]\|NUP155[hs] |
| AMEX60DD029808 | AMEX60DD029808 |
| AMEX60DDU001019815 | AMEX60DDU001019815 |
| AMEX60DD014189 | PARPI_0030117[nr]\|PRRC2A[hs] |
| AMEX60DDU001027783 | LOC112543511[nr] |
| AMEX60DDU001038326 | AMEX60DDU001038326 |
| AMEX60DD020934 | AMEX60DD020934 |
| AMEX60DDU001018306 | AMEX60DDU001018306 |
| AMEX60DD012588 | SPEN[nr] |
| AMEX60DD048460 | TOMM70 |
| AMEX60DDU001033808 | AMEX60DDU001033808 |
| AMEX60DDU001023586 | AMEX60DDU001023586 |
| AMEX60DDU001013888 | LOC109646289[nr]\|FLJ45337[hs] |
| AMEX60DDU001034804 | AMEX60DDU001034804 |
| AMEX60DD028467 | LOC116219103[nr] |
| AMEX60DDU001015919 | AMEX60DDU001015919 |
| AMEX60DD023131 | SPCS1 |
| AMEX60DD016086 | RPL18 |
| AMEX60DD028855 | LOC109975224[nr] |
| AMEX60DD037296 | RADX |
| AMEX60DD053541 | AMEX60DD053541 |
| AMEX60DD054860 | SUPT6H |
| AMEX60DDU001031581 | AMEX60DDU001031581 |
| AMEX60DDU001012686 | AMEX60DDU001012686 |
| AMEX60DD004956 | CLPP[nr] |
| AMEX60DDU001000649 | AMEX60DDU001000649 |
| AMEX60DDU001011913 | AMEX60DDU001011913 |
| AMEX60DD049938 | LOC115643736[nr]\|PRDM9[hs] |
| AMEX60DDU001029182 | AMEX60DDU001029182 |
| AMEX60DDU001032766 | D4764_16G0000910[nr] |
| AMEX60DDU001040385 | AMEX60DDU001040385 |
| AMEX60DDU001001414 | LOC111196626[nr] |
| AMEX60DDU001013145 | UY3_18610[nr] |
| AMEX60DDU001008273 | PARPI_0027245[nr] |
| AMEX60DDU001017102 | AMEX60DDU001017102 |
| AMEX60DD055825 | AMEX60DD055825 |
| AMEX60DD024053 | FBLN2 |
| AMEX60DDU001016085 | AMEX60DDU001016085 |
| AMEX60DDU001035575 | AMEX60DDU001035575 |
| AMEX60DDU001040265 | AMEX60DDU001040265 |
| AMEX60DDU001002255 | AMEX60DDU001002255 |
| AMEX60DD005085 | AAES_134613[nr]\|ABTB2[hs] |
| AMEX60DD053192 | LOC115850209[nr]\|AFAP1L2[hs] |

| | |
| --- | --- |
| AMEX60DD005926 | ADPRS[nr] |
| AMEX60DDU001030863 | AMEX60DDU001030863 |
| AMEX60DD019539 | MRPL37[nr] |
| AMEX60DD012414 | LOC115643950[nr]\|ZKSCAN8[hs] |
| AMEX60DDU001032491 | AMEX60DDU001032491 |
| AMEX60DDU001032362 | AMEX60DDU001032362 |
| AMEX60DDU001006517 | AMEX60DDU001006517 |
| AMEX60DD000963 | MTMR3 |
| AMEX60DDU001041064 | AMEX60DDU001041064 |
| AMEX60DD009528 | AMEX60DD009528 |
| AMEX60DD010370 | LOC115084588[nr] |
| AMEX60DD055915 | AMEX60DD055915 |
| AMEX60DDU001016163 | AMEX60DDU001016163 |
| AMEX60DD020698 | AMEX60DD020698 |
| AMEX60DDU001026882 | AMEX60DDU001026882 |
| AMEX60DD013193 | LOC115815316[nr] |
| AMEX60DDU001005371 | AMEX60DDU001005371 |
| AMEX60DDU001022196 | AMEX60DDU001022196 |
| AMEX60DDU001038761 | IP6K3[nr] |
| AMEX60DDU001033554 | AMEX60DDU001033554 |
| AMEX60DDU001042226 | AMEX60DDU001042226 |
| AMEX60DDU001027227 | AMEX60DDU001027227 |
| AMEX60DDU001012494 | AMEX60DDU001012494 |
| AMEX60DDU001017004 | AMEX60DDU001017004 |
| AMEX60DDU001018091 | LOC115089817[nr] |
| AMEX60DDU001023767 | AMEX60DDU001023767 |
| AMEX60DDU001033303 | AMEX60DDU001033303 |
| AMEX60DD040025 | AMEX60DD040025 |
| AMEX60DD014517 | LOC103049905[nr]\|MYO1F[hs] |
| AMEX60DD011196 | AMEX60DD011196 |
| AMEX60DD034802 | ZNF696[nr]\|ZNF3[hs] |
| AMEX60DD029735 | LRP1 |
| AMEX60DDU001031772 | AMEX60DDU001031772 |
| AMEX60DD014727 | AMEX60DD014727 |
| AMEX60DD019262 | AMEX60DD019262 |
| AMEX60DD027974 | CCDC189 |
| AMEX60DDU001033400 | IP6K3[nr] |
| AMEX60DDU001016607 | LOC112842973[nr] |
| AMEX60DDU001018451 | LOC115426258[nr]\|HARBI1[hs] |
| AMEX60DD002166 | DOCK10 |
| AMEX60DDU001038917 | LOC109141055[nr]\|ERVV-1[hs] |
| AMEX60DD014833 | AMEX60DD014833 |
| AMEX60DD015629 | AMEX60DD015629 |
| AMEX60DDU001030409 | LOC103178452[nr]\|PLEKHG3[hs] |
| AMEX60DDU001006947 | AMEX60DDU001006947 |

| | |
|---|---|
| AMEX60DD047032 | TMEM39A |
| AMEX60DDU001023765 | AMEX60DDU001023765 |
| AMEX60DDU001011365 | AMEX60DDU001011365 |
| AMEX60DDU001027957 | AMEX60DDU001027957 |
| AMEX60DDU001035147 | AMEX60DDU001035147 |
| AMEX60DD043622 | SULT6B1.5.S[nr]\|SULT6B1[hs] |
| AMEX60DD036694 | AMEX60DD036694 |
| AMEX60DD055522 | LOC106705147[nr] |
| AMEX60DDU001042047 | LOC103278924[nr] |
| AMEX60DD024335 | AMEX60DD024335 |
| AMEX60DDU001040327 | D9C73_028124[nr] |
| AMEX60DD048228 | DR999_PMT06664[nr]\|FANCB[hs] |
| AMEX60DD033003 | AMEX60DD033003 |
| AMEX60DD046627 | AMEX60DD046627 |
| AMEX60DDU001014224 | AMEX60DDU001014224 |
| AMEX60DDU001039994 | D9C73_028124[nr] |
| AMEX60DD029698 | PRIM1[nr] |
| AMEX60DDU001041148 | AMEX60DDU001041148 |
| AMEX60DDU001004011 | LOC115560418[nr] |
| AMEX60DD025176 | SYVN1 |
| AMEX60DDU001007778 | AMEX60DDU001007778 |
| AMEX60DDU001033196 | PARPI_0028727[nr] |
| AMEX60DDU001000425 | AMEX60DDU001000425 |
| AMEX60DDU001016945 | AMEX60DDU001016945 |
| AMEX60DD030868 | AMEX60DD030868 |
| AMEX60DDU001027173 | AMEX60DDU001027173 |
| AMEX60DD036725 | LOC103281476[nr]\|ZNF569[hs] |
| AMEX60DDU001007219 | RASAL1[nr] |
| AMEX60DD003927 | LINGO1 |
| AMEX60DD029171 | AMEX60DD029171 |
| AMEX60DDU001008969 | AMEX60DDU001008969 |
| AMEX60DD039305 | SOCS6 |
| AMEX60DD039278 | AMEX60DD039278 |
| AMEX60DD017960 | AMEX60DD017960 |
| AMEX60DDU001041139 | AMEX60DDU001041139 |
| AMEX60DD000437 | AMEX60DD000437 |
| AMEX60DDU001001904 | AMEX60DDU001001904 |
| AMEX60DDU001028458 | AMEX60DDU001028458 |
| AMEX60DDU001011117 | AMEX60DDU001011117 |
| AMEX60DDU001024439 | AMEX60DDU001024439 |
| AMEX60DDU001022528 | AMEX60DDU001022528 |
| AMEX60DD055767 | TMEM150A |
| AMEX60DDU001007323 | OLFM2.S[nr]\|OLFM2[hs] |
| AMEX60DD019637 | NRDC |
| AMEX60DD031787 | ANAPL_10634[nr]\|LMX1A[hs] |

| | |
| --- | --- |
| AMEX60DD042892 | PCBP2 |
| AMEX60DDU001013619 | AMEX60DDU001013619 |
| AMEX60DDU001014523 | AMEX60DDU001014523 |
| AMEX60DDU001020800 | AMEX60DDU001020800 |
| AMEX60DD004224 | RAB11A |
| AMEX60DDU001025952 | AMEX60DDU001025952 |
| AMEX60DD044250 | UBE2D2[nr] |
| AMEX60DDU001025400 | LOC106705729[nr] |
| AMEX60DD006153 | PABPC4 |
| AMEX60DDU001002805 | LOC115371064[nr] |
| AMEX60DD023494 | AMEX60DD023494 |
| AMEX60DD009165 | AMEX60DD009165 |
| AMEX60DDU001003371 | AMEX60DDU001003371 |
| AMEX60DD033234 | C2ORF50.L[nr]\|C2ORF50[hs] |
| AMEX60DD035205 | BIRC6 |
| AMEX60DDU001034325 | UY3_09865[nr]\|KIAA1702[hs] |
| AMEX60DDU001005725 | AMEX60DDU001005725 |
| AMEX60DDU001003943 | AMEX60DDU001003943 |
| AMEX60DD034983 | TIAM2 |
| AMEX60DD051170 | NMNAT1 |
| AMEX60DDU001040268 | AMEX60DDU001040268 |
| AMEX60DDU001034309 | AMEX60DDU001034309 |
| AMEX60DDU001028054 | XELAEV_18004848MG[nr] |
| AMEX60DDU001024177 | AMEX60DDU001024177 |
| AMEX60DDU001032908 | LOC106731944[nr] |
| AMEX60DD038480 | MBOAT1 |
| AMEX60DDU001007101 | AMEX60DDU001007101 |
| AMEX60DDU001037250 | AMEX60DDU001037250 |
| AMEX60DD030765 | AMEX60DD030765 |
| AMEX60DDU001016038 | LOC102461666[nr] |
| AMEX60DDU001023667 | AMEX60DDU001023667 |
| AMEX60DDU001030461 | AMEX60DDU001030461 |
| AMEX60DDU001039719 | AMEX60DDU001039719 |
| AMEX60DDU001000751 | AMEX60DDU001000751 |
| AMEX60DD045563 | RASL11B |
| AMEX60DDU001021791 | IP6K3[nr] |
| AMEX60DDU001031894 | AMEX60DDU001031894 |
| AMEX60DD031537 | LOC115475172[nr] |
| AMEX60DDU001005135 | KDRL.S[nr] |
| AMEX60DDU001034928 | LOC115014371[nr] |
| AMEX60DDU001037791 | AMEX60DDU001037791 |
| AMEX60DD005133 | AMEX60DD005133 |
| AMEX60DDU001011914 | AMEX60DDU001011914 |
| AMEX60DD056485 | LOC101601417[nr] |
| AMEX60DD053199 | TRUB1 |

| | |
| --- | --- |
| AMEX60DD019644 | EPS15 |
| AMEX60DD006747 | ETNK1 |
| AMEX60DDU001042061 | AMEX60DDU001042061 |
| AMEX60DD024375 | LOC115073044[nr]\|CHP2[hs] |
| AMEX60DD037623 | RPS6KA6 |
| AMEX60DD022316 | AMEX60DD022316 |
| AMEX60DD025553 | LOC114034879[nr]\|CCNQ[hs] |
| AMEX60DD034200 | AMEX60DD034200 |
| AMEX60DDU001042244 | AMEX60DDU001042244 |
| AMEX60DDU001026938 | AMEX60DDU001026938 |
| AMEX60DD046105 | MRPL35 |
| AMEX60DD020154 | AMEX60DD020154 |
| AMEX60DDU001013909 | AMEX60DDU001013909 |
| AMEX60DDU001038149 | AMEX60DDU001038149 |
| AMEX60DDU001003507 | AMEX60DDU001003507 |
| AMEX60DDU001025558 | AMEX60DDU001025558 |
| AMEX60DD014124 | YBX1[nr]\|YBX3[hs] |
| AMEX60DDU001007916 | AMEX60DDU001007916 |
| AMEX60DDU001013112 | LOC106731654[nr] |
| AMEX60DDU001032217 | AMEX60DDU001032217 |
| AMEX60DDU001034463 | LOC107125165[nr] |
| AMEX60DDU001021600 | AMEX60DDU001021600 |
| AMEX60DDU001010140 | SH_R122_JSM5CED3F[nr] |
| AMEX60DD001004 | EMID1 |
| AMEX60DD012222 | AMEX60DD012222 |
| AMEX60DDU001034497 | AMEX60DDU001034497 |
| AMEX60DDU001002228 | AMEX60DDU001002228 |
| AMEX60DDU001037155 | LOC106733090[nr] |
| AMEX60DD022930 | AMEX60DD022930 |
| AMEX60DD001436 | AAES_74569[nr]\|LRRTM4[hs] |
| AMEX60DD005786 | AMEX60DD005786 |
| AMEX60DDU001011993 | AMEX60DDU001011993 |
| AMEX60DDU001023008 | AMEX60DDU001023008 |
| AMEX60DDU001003111 | AMEX60DDU001003111 |
| AMEX60DD040742 | LOC115460485[nr] |
| AMEX60DDU001014690 | AMEX60DDU001014690 |
| AMEX60DD047462 | AMEX60DD047462 |
| AMEX60DDU001025426 | AMEX60DDU001025426 |
| AMEX60DD001229 | FER1L5 |
| AMEX60DDU001030912 | E1301_TTI020127[nr] |
| AMEX60DDU001000003 | AMEX60DDU001000003 |
| AMEX60DDU001040939 | AMEX60DDU001040939 |
| AMEX60DD046722 | LOC112435902[nr] |
| AMEX60DD049878 | LRIF1 |
| AMEX60DDU001007067 | AMEX60DDU001007067 |

| | |
| --- | --- |
| AMEX60DD019915 | AMEX60DD019915 |
| AMEX60DDU001014525 | AMEX60DDU001014525 |
| AMEX60DDU001016554 | AMEX60DDU001016554 |
| AMEX60DDU001005557 | LOC115576546[nr] |
| AMEX60DDU001041409 | AMEX60DDU001041409 |
| AMEX60DD009671 | NOB1 |
| AMEX60DDU001020986 | PARPI_0008722[nr] |
| AMEX60DDU001022605 | LOC108703992[nr] |
| AMEX60DDU001013008 | LOC114595149[nr] |
| AMEX60DD009901 | ATXN7L3[nr] |
| AMEX60DD040227 | ZNF706 |
| AMEX60DD036562 | RRP36 |
| AMEX60DDU001014273 | AMEX60DDU001014273 |
| AMEX60DD049544 | SESN3 |
| AMEX60DDU001001192 | AMEX60DDU001001192 |
| AMEX60DD024186 | GNAI2 |
| AMEX60DD014160 | KLHL26 |
| AMEX60DD020932 | COG7 |
| AMEX60DD033241 | ATP6V1C2 |
| AMEX60DD049856 | AMEX60DD049856 |
| AMEX60DD013951 | AMEX60DD013951 |
| AMEX60DDU001030188 | AMEX60DDU001030188 |
| AMEX60DDU001031782 | AMEX60DDU001031782 |
| AMEX60DDU001039445 | AMEX60DDU001039445 |
| AMEX60DDU001033930 | AMEX60DDU001033930 |
| AMEX60DDU001031893 | AMEX60DDU001031893 |
| AMEX60DD033973 | RNGTT[nr] |
| AMEX60DDU001018587 | AMEX60DDU001018587 |
| AMEX60DDU001022471 | AMEX60DDU001022471 |
| AMEX60DD028410 | LOC102357651[nr] |
| AMEX60DD003300 | FRMD5[nr]\|YLPM1[hs] |
| AMEX60DDU001008023 | AMEX60DDU001008023 |
| AMEX60DDU001041418 | AMEX60DDU001041418 |
| AMEX60DD027003 | DR999_PMT12225[nr]\|PPDPF[hs] |
| AMEX60DD019738 | LOC115656686[nr]\|CYP4A11[hs] |
| AMEX60DDU001007641 | AMEX60DDU001007641 |
| AMEX60DDU001002963 | AMEX60DDU001002963 |
| AMEX60DDU001036312 | AMEX60DDU001036312 |
| AMEX60DDU001018021 | AMEX60DDU001018021 |
| AMEX60DD051949 | LOC113843933[nr]\|GRID1[hs] |
| AMEX60DDU001018066 | AMEX60DDU001018066 |
| AMEX60DD046677 | LOC101166204[nr]\|ENV[hs] |
| AMEX60DD046127 | EOD39_20255[nr]\|THNSL2[hs] |
| AMEX60DD011470 | ABCD4 |
| AMEX60DDU001011019 | AMEX60DDU001011019 |

| | |
| --- | --- |
| AMEX60DDU001000479 | LOC114595149[nr] |
| AMEX60DD018081 | MONAX_5E043606[nr]\|TMEM145[hs] |
| AMEX60DDU001017516 | AMEX60DDU001017516 |
| AMEX60DDU001008548 | LOC115088534[nr] |
| AMEX60DDU001005925 | AMEX60DDU001005925 |
| AMEX60DD025153 | AMEX60DD025153 |
| AMEX60DD003896 | AMEX60DD003896 |
| AMEX60DD002923 | MTHFD2 |
| AMEX60DDU001038843 | AMEX60DDU001038843 |
| AMEX60DDU001020854 | AMEX60DDU001020854 |
| AMEX60DD035345 | LOC102452820[nr]\|GLIPR1[hs] |
| AMEX60DDU001035803 | AMEX60DDU001035803 |
| AMEX60DDU001026288 | AMEX60DDU001026288 |
| AMEX60DD046020 | AMEX60DD046020 |
| AMEX60DD006209 | CWF19L1 |
| AMEX60DD006643 | CWF19L1 |
| AMEX60DDU001023357 | AMEX60DDU001023357 |
| AMEX60DDU001025563 | AMEX60DDU001025563 |
| AMEX60DDU001016626 | AMEX60DDU001016626 |
| AMEX60DDU001001538 | LOC112547415[nr] |
| AMEX60DD017426 | CNOT3 |
| AMEX60DDU001016319 | AMEX60DDU001016319 |
| AMEX60DDU001020628 | GSONMT00055939001[nr] |
| AMEX60DDU001015937 | AMEX60DDU001015937 |
| AMEX60DD000974 | AMEX60DD000974 |
| AMEX60DDU001006106 | AMEX60DDU001006106 |
| AMEX60DD004133 | EDC3 |
| AMEX60DDU001017523 | AMEX60DDU001017523 |
| AMEX60DD008129 | LOC104036083[nr] |
| AMEX60DDU001011715 | AMEX60DDU001011715 |
| AMEX60DDU001027238 | LOC107604124[nr]\|FAM234B[hs] |
| AMEX60DD008147 | ATP5F1C |
| AMEX60DD022476 | AMEX60DD022476 |
| AMEX60DD037208 | AMEX60DD037208 |
| AMEX60DD038255 | AMEX60DD038255 |
| AMEX60DD041436 | AMEX60DD041436 |
| AMEX60DDU001000243 | AMEX60DDU001000243 |
| AMEX60DDU001029710 | AMEX60DDU001029710 |
| AMEX60DDU001023566 | AMEX60DDU001023566 |
| AMEX60DDU001016581 | PARPI_0008722[nr]\|HCG_1642748[hs] |
| AMEX60DDU001036605 | AMEX60DDU001036605 |
| AMEX60DDU001007924 | AMEX60DDU001007924 |
| AMEX60DDU001029893 | AMEX60DDU001029893 |
| AMEX60DDU001028691 | LOC101166204[nr]\|ENV[hs] |
| AMEX60DDU001032441 | LOC111747560[nr]\|ZNF300[hs] |

| | |
|---|---|
| AMEX60DD043846 | SLC25A51 |
| AMEX60DDU001002478 | LOC115388170[nr] |
| AMEX60DDU001011323 | LOC106733090[nr] |
| AMEX60DD010579 | BTN1A1 |
| AMEX60DDU001028480 | AMEX60DDU001028480 |
| AMEX60DD020515 | AMEX60DD020515 |
| AMEX60DD051083 | PTGS1 |
| AMEX60DDU001010083 | LOC106703295[nr] |
| AMEX60DD020132 | LOC114789635[nr]\|ZNF658[hs] |
| AMEX60DD031157 | CEP112 |
| AMEX60DDU001019636 | LOC106732794[nr] |
| AMEX60DDU001007084 | LOC114441791[nr] |
| AMEX60DDU001006405 | LOC115569969[nr] |
| AMEX60DDU001022143 | LOC111565595[nr] |
| AMEX60DDU001042183 | AMEX60DDU001042183 |
| AMEX60DD055525 | N338_01062[nr]\|DIP2A[hs] |
| AMEX60DDU001030928 | AMEX60DDU001030928 |
| AMEX60DD022864 | AMEX60DD022864 |
| AMEX60DD056321 | TTLL4 |
| AMEX60DD030778 | METTL23 |
| AMEX60DDU001027075 | AMEX60DDU001027075 |
| AMEX60DDU001022101 | AMEX60DDU001022101 |
| AMEX60DD011315 | CYP46A1.1.L[nr]\|CYP46A1[hs] |
| AMEX60DDU001035870 | AMEX60DDU001035870 |
| AMEX60DDU001020807 | AMEX60DDU001020807 |
| AMEX60DDU001021019 | LOC112543511[nr] |
| AMEX60DD034561 | WDR27 |
| AMEX60DD026118 | LOC115083929[nr]\|ZNF208[hs] |
| AMEX60DD020204 | LOC108803380[nr]\|ZNF84[hs] |
| AMEX60DD030617 | B3GNTL1 |
| AMEX60DDU001037471 | AMEX60DDU001037471 |
| AMEX60DD049018 | RB[nr]\|RB1[hs] |
| AMEX60DDU001021421 | AMEX60DDU001021421 |
| AMEX60DD030175 | MAML1 |
| AMEX60DDU001019409 | LDHB |
| AMEX60DDU001013454 | LOC115097463[nr] |
| AMEX60DD027909 | BRD8 |
| AMEX60DD046230 | AMEX60DD046230 |
| AMEX60DD046231 | AMEX60DD046231 |
| AMEX60DD056706 | LOC103305723[nr] |
| AMEX60DD055235 | AMEX60DD055235 |
| AMEX60DDU001034971 | AMEX60DDU001034971 |
| AMEX60DDU001031583 | AMEX60DDU001031583 |
| AMEX60DDU001033815 | LOC115384260[nr] |
| AMEX60DDU001028343 | AMEX60DDU001028343 |

| | |
|---|---|
| AMEX60DDU001016864 | LOC115476054[nr] |
| AMEX60DD053456 | LOC115480475[nr]\|MZT2A[hs] |
| AMEX60DD022434 | AMEX60DD022434 |
| AMEX60DDU001009379 | AMEX60DDU001009379 |
| AMEX60DDU001012041 | AMEX60DDU001012041 |
| AMEX60DDU001006651 | CLINT1 |
| AMEX60DD024502 | CYP2C8[hs] |
| AMEX60DDU001015680 | AMEX60DDU001015680 |
| AMEX60DDU001008467 | AMEX60DDU001008467 |
| AMEX60DD045578 | ZAR1 |
| AMEX60DD027073 | ZBTB46 |
| AMEX60DDU001036934 | AMEX60DDU001036934 |
| AMEX60DD031006 | AMEX60DD031006 |
| AMEX60DD017791 | DR999_PMT18419[nr]\|HTR3E[hs] |
| AMEX60DDU001041385 | AMEX60DDU001041385 |
| AMEX60DDU001000539 | LOC114595149[nr] |
| AMEX60DDU001025992 | AMEX60DDU001025992 |
| AMEX60DDU001001404 | D9C73_028124[nr] |
| AMEX60DDU001019595 | AMEX60DDU001019595 |
| AMEX60DD041176 | CDC20B |
| AMEX60DDU001008565 | AMEX60DDU001008565 |
| AMEX60DDU001040926 | AMEX60DDU001040926 |
| AMEX60DD036576 | AMEX60DD036576 |
| AMEX60DDU001013344 | AMEX60DDU001013344 |
| AMEX60DD026476 | LOC114645960[nr] |
| AMEX60DD023548 | CAV3 |
| AMEX60DD048414 | CEP97 |
| AMEX60DDU001000965 | AMEX60DDU001000965 |
| AMEX60DD008866 | PHTF1 |
| AMEX60DDU001010475 | LOC115825445[nr] |
| AMEX60DDU001031505 | LOC100538538[nr] |
| AMEX60DDU001002050 | KLHDC9 |
| AMEX60DD037237 | RPL39 |
| AMEX60DD042897 | AMEX60DD042897 |
| AMEX60DD051565 | GSONMT00010417001[nr]\|CAMTA1[hs] |
| AMEX60DDU001021710 | AMEX60DDU001021710 |
| AMEX60DDU001023284 | LOC106705746[nr]\|ERV3-2[hs] |
| AMEX60DDU001003354 | AMEX60DDU001003354 |
| AMEX60DDU001022773 | AMEX60DDU001022773 |
| AMEX60DD021484 | LOC108698892[nr]\|TMEM161B[hs] |
| AMEX60DD023892 | LOC108698892[nr]\|TMEM161B[hs] |
| AMEX60DD028561 | LOC108698892[nr]\|TMEM161B[hs] |
| AMEX60DD032698 | KCNK3 |
| AMEX60DDU001022928 | UY3_04330[nr] |
| AMEX60DDU001012440 | AMEX60DDU001012440 |

| | |
| --- | --- |
| AMEX60DDU001010436 | LOC115151306[nr] |
| AMEX60DDU001037810 | AMEX60DDU001037810 |
| AMEX60DD018200 | LOC115471913[nr]\|FMO5[hs] |
| AMEX60DD017472 | AMEX60DD017472 |
| AMEX60DDU001004678 | AMEX60DDU001004678 |
| AMEX60DDU001039507 | AMEX60DDU001039507 |
| AMEX60DDU001025911 | AMEX60DDU001025911 |
| AMEX60DDU001002765 | LOC102461666[nr] |
| AMEX60DDU001025462 | AMEX60DDU001025462 |
| AMEX60DD030095 | AMEX60DD030095 |
| AMEX60DD014908 | ZNF687 |
| AMEX60DDU001007851 | LOC114606059[nr]\|NCBP2[hs] |
| AMEX60DD027084 | AMEX60DD027084 |
| AMEX60DDU001013748 | AMEX60DDU001013748 |
| AMEX60DD042945 | HINT1[nr] |
| AMEX60DDU001025517 | LOC103281815[nr]\|RTL1[hs] |
| AMEX60DDU001001027 | LOC101944505[nr] |
| AMEX60DD043054 | ERCC6L2 |
| AMEX60DDU001034390 | AMEX60DDU001034390 |
| AMEX60DD024760 | LOC105718023[nr]\|SNRPD2[hs] |
| AMEX60DD012113 | AMEX60DD012113 |
| AMEX60DDU001023716 | AMEX60DDU001023716 |
| AMEX60DD028694 | D4764_18G0012740[nr] |
| AMEX60DDU001000051 | LOC112545447[nr] |
| AMEX60DDU001011620 | LOC108713520[nr] |
| AMEX60DDU001035179 | AMEX60DDU001035179 |
| AMEX60DD029081 | AMEX60DD029081 |
| AMEX60DD052584 | AMEX60DD052584 |
| AMEX60DD037199 | THOC2 |
| AMEX60DDU001034773 | ASZ78_004777[nr]\|CNOT6[hs] |
| AMEX60DD015036 | LOC102461666[nr] |
| AMEX60DD030354 | PANK3 |
| AMEX60DDU001041757 | AMEX60DDU001041757 |
| AMEX60DDU001032178 | AMEX60DDU001032178 |
| AMEX60DD013521 | AMEX60DD013521 |
| AMEX60DDU001012862 | PDE4DIP |
| AMEX60DDU001022520 | AMEX60DDU001022520 |
| AMEX60DDU001000686 | AMEX60DDU001000686 |
| AMEX60DDU001000816 | XELAEV_18035216MG[nr] |
| AMEX60DD055419 | LOC110013622[nr] |
| AMEX60DD009496 | AMEX60DD009496 |
| AMEX60DDU001017392 | LOC112543511[nr] |
| AMEX60DD011477 | LIN52 |
| AMEX60DDU001020314 | AMEX60DDU001020314 |
| AMEX60DD004225 | DENND4A[nr] |

| | |
|---|---|
| AMEX60DDU001004336 | ROHU_007131[nr] |
| AMEX60DDU001030379 | AMEX60DDU001030379 |
| AMEX60DD006284 | PHYH |
| AMEX60DD000927 | OAS3 |
| AMEX60DDU001002021 | AMEX60DDU001002021 |
| AMEX60DD023627 | LOC113052382[nr]\|NYNRIN[hs] |
| AMEX60DDU001029665 | LOC115400030[nr] |
| AMEX60DDU001024469 | LOC106732794[nr] |
| AMEX60DDU001011093 | AMEX60DDU001011093 |
| AMEX60DD038032 | BMPER[hs] |
| AMEX60DD055594 | AMEX60DD055594 |
| AMEX60DDU001031857 | ZFP91 |
| AMEX60DD048165 | ITGBL1 |
| AMEX60DDU001014019 | AMEX60DDU001014019 |
| AMEX60DDU001028539 | AMEX60DDU001028539 |
| AMEX60DDU001035208 | AMEX60DDU001035208 |
| AMEX60DD000007 | LOC108803380[nr]\|ZNF268[hs] |
| AMEX60DDU001008572 | AMEX60DDU001008572 |
| AMEX60DD010261 | RPL23 |
| AMEX60DDU001031459 | AMEX60DDU001031459 |
| AMEX60DDU001005804 | AMEX60DDU001005804 |
| AMEX60DDU001001738 | AMEX60DDU001001738 |
| AMEX60DDU001010023 | AMEX60DDU001010023 |
| AMEX60DD007645 | AMEX60DD007645 |
| AMEX60DD024361 | AMEX60DD024361 |
| AMEX60DDU001032311 | DPX16_17940[nr] |
| AMEX60DDU001021151 | AMEX60DDU001021151 |
| AMEX60DD031193 | N/A |
| AMEX60DDU001008122 | AMEX60DDU001008122 |
| AMEX60DDU001019594 | LOC115075634[nr] |
| AMEX60DDU001042050 | AMEX60DDU001042050 |
| AMEX60DDU001032840 | VPS33B |
| AMEX60DDU001034991 | LOC102444972[nr] |
| AMEX60DD042400 | LOC108705351[nr]\|HEXB[hs] |
| AMEX60DD009490 | AMEX60DD009490 |
| AMEX60DDU001034480 | AMEX60DDU001034480 |
| AMEX60DD045944 | AMEX60DD045944 |
| AMEX60DDU001003446 | AMEX60DDU001003446 |
| AMEX60DD000566 | TCTN2[nr] |
| AMEX60DDU001013527 | AMEX60DDU001013527 |
| AMEX60DD003211 | FGF12 |
| AMEX60DDU001037208 | LOC111848153[nr]\|HES1[hs] |
| AMEX60DDU001013393 | AMEX60DDU001013393 |
| AMEX60DD022464 | AGR2[hs] |
| AMEX60DDU001022336 | LOC102361187[nr] |

| | |
|---|---|
| AMEX60DD027435 | PTPN1 |
| AMEX60DDU001031785 | AMEX60DDU001031785 |
| AMEX60DDU001013230 | AMEX60DDU001013230 |
| AMEX60DD043349 | AMEX60DD043349 |
| AMEX60DDU001004730 | AMEX60DDU001004730 |
| AMEX60DD031741 | LOC102744705[nr]\|ADGRL1[hs] |
| AMEX60DDU001002258 | AMEX60DDU001002258 |
| AMEX60DD025192 | CDC42EP2 |
| AMEX60DDU001018665 | LOC115460730[nr] |
| AMEX60DDU001017851 | LOC108713579[nr] |
| AMEX60DD044346 | FOCAD |
| AMEX60DD028721 | DUSP1 |
| AMEX60DDU001001113 | AMEX60DDU001001113 |
| AMEX60DDU001000454 | AMEX60DDU001000454 |
| AMEX60DD047856 | RFX8[nr]\|FLJ42986[hs] |
| AMEX60DD028469 | LOC115474505[nr]\|KATNB1[hs] |
| AMEX60DD008675 | AMEX60DD008675 |
| AMEX60DD032590 | ABHD1[nr]\|ABHD3[hs] |
| AMEX60DDU001026625 | LOC102934264[nr] |
| AMEX60DDU001001071 | XELAEV_18022447MG[nr] |
| AMEX60DD024899 | FBXO46 |
| AMEX60DD005104 | LOC109975224[nr] |
| AMEX60DD008904 | LOC115480088[nr]\|CYP2C8[hs] |
| AMEX60DDU001003093 | LOC112543511[nr] |
| AMEX60DD041585 | AMEX60DD041585 |
| AMEX60DDU001001460 | AMEX60DDU001001460 |
| AMEX60DDU001013855 | AMEX60DDU001013855 |
| AMEX60DDU001024314 | AMEX60DDU001024314 |
| AMEX60DD007114 | MRPL18.L[nr]\|MRPL18[hs] |
| AMEX60DDU001021981 | AMEX60DDU001021981 |
| AMEX60DDU001023868 | AMEX60DDU001023868 |
| AMEX60DD005414 | AMEX60DD005414 |
| AMEX60DDU001036145 | LOC109075683[nr] |
| AMEX60DD035261 | AMEX60DD035261 |
| AMEX60DD055271 | HSPD1 |
| AMEX60DDU001037695 | AMEX60DDU001037695 |
| AMEX60DD044800 | ELF2 |
| AMEX60DDU001031005 | INTS7 |
| AMEX60DDU001014478 | AMEX60DDU001014478 |
| AMEX60DDU001041515 | AMEX60DDU001041515 |
| AMEX60DD001978 | AMEX60DD001978 |
| AMEX60DDU001040807 | AMEX60DDU001040807 |
| AMEX60DD004802 | DR999_PMT17570[nr]\|RNF141[hs] |
| AMEX60DDU001017337 | AMEX60DDU001017337 |
| AMEX60DD005048 | LOC108269271[nr]\|SELENOT[hs] |

| | |
| --- | --- |
| AMEX60DDU001017528 | AMEX60DDU001017528 |
| AMEX60DD043115 | LOC104019231[nr]\|SMARCA2[hs] |
| AMEX60DDU001011775 | LOC115815443[nr] |
| AMEX60DDU001014693 | AMEX60DDU001014693 |
| AMEX60DD029367 | GCAT.S[nr]\|GCAT[hs] |
| AMEX60DD004940 | LOC104507467[nr]\|METTL15[hs] |
| AMEX60DD006132 | AMEX60DD006132 |
| AMEX60DD021565 | PARPI_0026573[nr] |
| AMEX60DDU001032185 | LOC114650997[nr]\|FLJ45337[hs] |
| AMEX60DDU001018207 | AMEX60DDU001018207 |
| AMEX60DD055703 | SCRN3 |
| AMEX60DDU001010648 | DPX16_18210[nr] |
| AMEX60DD027980 | SEPTIN1[nr]\|SEPTIN4[hs] |
| AMEX60DD018596 | LOC115097463[nr]\|LOC100130764[hs] |
| AMEX60DD028656 | LOC115472519[nr] |
| AMEX60DD031704 | TECR |
| AMEX60DD025982 | USP22 |
| AMEX60DDU001023651 | AMEX60DDU001023651 |
| AMEX60DDU001002204 | AMEX60DDU001002204 |
| AMEX60DDU001019951 | AMEX60DDU001019951 |
| AMEX60DDU001011624 | LOC115371064[nr] |
| AMEX60DD010812 | WDR46 |
| AMEX60DDU001016812 | LOC110438973[nr] |
| AMEX60DDU001008368 | LOC115089817[nr] |
| AMEX60DDU001014057 | AMEX60DDU001014057 |
| AMEX60DDU001002736 | CDK7 |
| AMEX60DD005384 | CITED4[nr]\|CITED2[hs] |
| AMEX60DDU001035399 | AMEX60DDU001035399 |
| AMEX60DDU001030165 | AMEX60DDU001030165 |
| AMEX60DD047976 | AMEX60DD047976 |
| AMEX60DDU001020112 | LOC496091[nr] |
| AMEX60DD005801 | LOC115815443[nr] |
| AMEX60DDU001040716 | AMEX60DDU001040716 |
| AMEX60DD037986 | ITGA9 |
| AMEX60DD018671 | D9C73_028119[nr] |
| AMEX60DDU001004739 | AMEX60DDU001004739 |
| AMEX60DD019992 | TESK2 |
| AMEX60DD050508 | AMEX60DD050508 |
| AMEX60DDU001001017 | AMEX60DDU001001017 |
| AMEX60DDU001009531 | LOC112547415[nr] |
| AMEX60DDU001021821 | AMEX60DDU001021821 |
| AMEX60DDU001014418 | LOC116059065[nr] |
| AMEX60DD035924 | SOCS5 |
| AMEX60DDU001025217 | AMEX60DDU001025217 |
| AMEX60DD025860 | AMEX60DD025860 |

| | |
| --- | --- |
| AMEX60DDU001012358 | AMEX60DDU001012358 |
| AMEX60DDU001013164 | FAM131B |
| AMEX60DD017795 | AMEX60DD017795 |
| AMEX60DD019301 | WLS |
| AMEX60DDU001001307 | LOC115815316[nr] |
| AMEX60DD003041 | LOC112543511[nr] |
| AMEX60DDU001033734 | AMEX60DDU001033734 |
| AMEX60DD055861 | RIF1 |
| AMEX60DD031002 | AMEX60DD031002 |
| AMEX60DDU001033904 | XELAEV_18022388MG[nr] |
| AMEX60DDU001007213 | IP6K3[nr] |
| AMEX60DD036971 | LOC115474338[nr]\|HSF2[hs] |
| AMEX60DDU001042222 | AMEX60DDU001042222 |
| AMEX60DDU001023570 | HNRNPA1[nr] |
| AMEX60DD052630 | EXOC6 |
| AMEX60DDU001035383 | LOC112545447[nr] |
| AMEX60DDU001001626 | AMEX60DDU001001626 |
| AMEX60DDU001011189 | AMEX60DDU001011189 |
| AMEX60DD015507 | NDRG4 |
| AMEX60DD003061 | RPS12 |
| AMEX60DDU001030162 | AMEX60DDU001030162 |
| AMEX60DDU001037552 | AMEX60DDU001037552 |
| AMEX60DD011179 | IRF2BPL |
| AMEX60DD056038 | CFAP221 |
| AMEX60DD030688 | LOC115090815[nr]\|BMERB1[hs] |
| AMEX60DD030533 | LOC102346174[nr]\|GSG1L[hs] |
| AMEX60DDU001038747 | AMEX60DDU001038747 |
| AMEX60DDU001013377 | AMEX60DDU001013377 |
| AMEX60DDU001038902 | AMEX60DDU001038902 |
| AMEX60DD040155 | AMEX60DD040155 |
| AMEX60DDU001018803 | AMEX60DDU001018803 |
| AMEX60DD040231 | NCALD |
| AMEX60DD017930 | AMEX60DD017930 |
| AMEX60DD039126 | CDC123[hs] |
| AMEX60DDU001026834 | LOC115381268[nr] |
| AMEX60DD017366 | CACNG8.L[nr] |
| AMEX60DD029241 | AMEX60DD029241 |
| AMEX60DD009749 | MRC2 |
| AMEX60DDU001017233 | AMEX60DDU001017233 |
| AMEX60DD054287 | LOC110438973[nr] |
| AMEX60DD043923 | RNF38 |
| AMEX60DDU001002808 | DPX16_9931[nr] |
| AMEX60DDU001042075 | AMEX60DDU001042075 |
| AMEX60DDU001030163 | AMEX60DDU001030163 |
| AMEX60DDU001003130 | AMEX60DDU001003130 |

| | |
|---|---|
| AMEX60DDU001032700 | AMEX60DDU001032700 |
| AMEX60DDU001025537 | AMEX60DDU001025537 |
| AMEX60DDU001030675 | AMEX60DDU001030675 |
| AMEX60DD047411 | DV515_00006562[nr]\|ATP5PF[hs] |
| AMEX60DDU001031225 | AMEX60DDU001031225 |
| AMEX60DD056447 | LOC100565347[nr]\|ZNF268[hs] |
| AMEX60DDU001017595 | AMEX60DDU001017595 |
| AMEX60DDU001036916 | AMEX60DDU001036916 |
| AMEX60DD012354 | AMEX60DD012354 |
| AMEX60DDU001008632 | LOC115472484[nr] |
| AMEX60DDU001038105 | AMEX60DDU001038105 |
| AMEX60DDU001039846 | LOC114430585[nr]\|ENV[hs] |
| AMEX60DDU001012074 | AMEX60DDU001012074 |
| AMEX60DDU001028790 | AMEX60DDU001028790 |
| AMEX60DD001760 | LOC101953726[nr]\|MEGF6[hs] |
| AMEX60DD017688 | AMEX60DD017688 |
| AMEX60DDU001020725 | AMEX60DDU001020725 |
| AMEX60DDU001011690 | AMEX60DDU001011690 |
| AMEX60DDU001013262 | LOC112547415[nr] |
| AMEX60DD022237 | AMEX60DD022237 |
| AMEX60DD047480 | AMEX60DD047480 |
| AMEX60DDU001039221 | AMEX60DDU001039221 |
| AMEX60DD047271 | AMEX60DD047271 |
| AMEX60DDU001022116 | AMEX60DDU001022116 |
| AMEX60DD002854 | CHMP7 |
| AMEX60DDU001028488 | AMEX60DDU001028488 |
| AMEX60DDU001012306 | AMEX60DDU001012306 |
| AMEX60DDU001020047 | AMEX60DDU001020047 |
| AMEX60DDU001003239 | AMEX60DDU001003239 |
| AMEX60DDU001011336 | AMEX60DDU001011336 |
| AMEX60DDU001017140 | AMEX60DDU001017140 |
| AMEX60DD048676 | AMEX60DD048676 |
| AMEX60DDU001033950 | AMEX60DDU001033950 |
| AMEX60DD017846 | BBS2[hs] |
| AMEX60DDU001010683 | LOC115470869[nr] |
| AMEX60DDU001017011 | AMEX60DDU001017011 |
| AMEX60DD019869 | E2I00_015745[nr]\|ARMH1[hs] |
| AMEX60DDU001034345 | AMEX60DDU001034345 |
| AMEX60DDU001033804 | AMEX60DDU001033804 |
| AMEX60DDU001001209 | AMEX60DDU001001209 |
| AMEX60DD035152 | FRK |
| AMEX60DD007446 | LOC113746826[nr] |
| AMEX60DDU001040400 | AMEX60DDU001040400 |
| AMEX60DDU001023115 | LOC108696546[nr] |
| AMEX60DD054595 | L345_04868[nr]\|CLUH[hs] |

| | |
|---|---|
| AMEX60DD021551 | AMEX60DD021551 |
| AMEX60DD000414 | KLHL22 |
| AMEX60DD045385 | PRIMPOL |
| AMEX60DD005592 | AMEX60DD005592 |
| AMEX60DDU001024459 | LOC112547415[nr] |
| AMEX60DDU001004256 | AMEX60DDU001004256 |
| AMEX60DD026903 | AMEX60DD026903 |
| AMEX60DDU001020984 | LOC112543511[nr] |
| AMEX60DDU001034453 | AMEX60DDU001034453 |
| AMEX60DD002784 | EGK_18751[nr]\|LGI1[hs] |
| AMEX60DDU001004210 | AMEX60DDU001004210 |
| AMEX60DDU001027794 | AMEX60DDU001027794 |
| AMEX60DD051200 | AMEX60DD051200 |
| AMEX60DDU001011209 | TRANK1 |
| AMEX60DDU001018201 | LOC102461666[nr] |
| AMEX60DD021909 | MPP6 |
| AMEX60DDU001026012 | AMEX60DDU001026012 |
| AMEX60DDU001013625 | AMEX60DDU001013625 |
| AMEX60DDU001000451 | AMEX60DDU001000451 |
| AMEX60DD044631 | IFT74 |
| AMEX60DDU001012191 | LOC112844208[nr] |
| AMEX60DD017684 | AMEX60DD017684 |
| AMEX60DDU001009466 | LOC102348975[nr] |
| AMEX60DD028035 | AMEX60DD028035 |
| AMEX60DDU001004684 | LOC112547415[nr] |
| AMEX60DDU001005298 | AMEX60DDU001005298 |
| AMEX60DD034186 | CEP43 |
| AMEX60DDU001025161 | AMEX60DDU001025161 |
| AMEX60DD004244 | AMEX60DD004244 |
| AMEX60DDU001026776 | AMEX60DDU001026776 |
| AMEX60DDU001026432 | AMEX60DDU001026432 |
| AMEX60DD016820 | NAXE.L[nr]\|NAXE[hs] |
| AMEX60DD037592 | AMEX60DD037592 |
| AMEX60DDU001040860 | AMEX60DDU001040860 |
| AMEX60DDU001015297 | AMEX60DDU001015297 |
| AMEX60DDU001015415 | AMEX60DDU001015415 |
| AMEX60DDU001023017 | AMEX60DDU001023017 |
| AMEX60DDU001003317 | AMEX60DDU001003317 |
| AMEX60DD005671 | AMEX60DD005671 |
| AMEX60DD016459 | AMEX60DD016459 |
| AMEX60DDU001007698 | AMEX60DDU001007698 |
| AMEX60DDU001031970 | AMEX60DDU001031970 |
| AMEX60DD008111 | AMEX60DD008111 |
| AMEX60DD046921 | CCDC58 |
| AMEX60DD032790 | LOC112545658[nr] |

| | |
| --- | --- |
| AMEX60DDU001027177 | AMEX60DDU001027177 |
| AMEX60DDU001007657 | AMEX60DDU001007657 |
| AMEX60DD056285 | LOC115474511[nr]\|BCS1L[hs] |
| AMEX60DDU001037237 | AMEX60DDU001037237 |
| AMEX60DD003274 | AMEX60DD003274 |
| AMEX60DD004300 | AMEX60DD004300 |
| AMEX60DD027515 | AMEX60DD027515 |
| AMEX60DD050986 | CDC26 |
| AMEX60DD025557 | PNCK |
| AMEX60DDU001028399 | LOC115075634[nr] |
| AMEX60DDU001028119 | AMEX60DDU001028119 |
| AMEX60DD038187 | AMEX60DD038187 |
| AMEX60DD014831 | NOP9 |
| AMEX60DDU001042012 | LOC115815443[nr] |
| AMEX60DDU001015939 | AMEX60DDU001015939 |
| AMEX60DD046467 | PRDM9[nr]\|ZNF84[hs] |
| AMEX60DDU001026474 | LOC111947635[nr] |
| AMEX60DDU001025676 | LOC114595149[nr] |
| AMEX60DDU001002177 | AMEX60DDU001002177 |
| AMEX60DD036486 | LOC115125026[nr] |
| AMEX60DDU001001717 | AMEX60DDU001001717 |
| AMEX60DDU001009710 | LOC115478996[nr] |
| AMEX60DD054601 | USP32 |
| AMEX60DDU001025004 | AMEX60DDU001025004 |
| AMEX60DD039141 | AMEX60DD039141 |
| AMEX60DDU001003386 | AMEX60DDU001003386 |
| AMEX60DDU001036843 | AMEX60DDU001036843 |
| AMEX60DD050888 | AMEX60DD050888 |
| AMEX60DD053396 | LHPP |
| AMEX60DD020203 | LOC114595135[nr]\|ZNF850[hs] |
| AMEX60DDU001004692 | LOC102444972[nr] |
| AMEX60DDU001036670 | AMEX60DDU001036670 |
| AMEX60DDU001014254 | AMEX60DDU001014254 |
| AMEX60DD055338 | LOC115093843[nr]\|KCNH3[hs] |
| AMEX60DD046027 | NELFA |
| AMEX60DDU001015966 | LOC109195120[nr] |
| AMEX60DDU001030592 | AMEX60DDU001030592 |
| AMEX60DDU001025972 | LOC107685937[nr] |
| AMEX60DD041432 | SPAG8 |
| AMEX60DD054087 | AKAP1 |
| AMEX60DDU001024334 | AMEX60DDU001024334 |
| AMEX60DD010277 | AMEX60DD010277 |
| AMEX60DDU001014132 | AMEX60DDU001014132 |
| AMEX60DDU001041827 | AMEX60DDU001041827 |
| AMEX60DD015909 | AMEX60DD015909 |

| | |
|---|---|
| AMEX60DDU001036839 | AMEX60DDU001036839 |
| AMEX60DD001303 | LOC102350047[nr]\|SEC24C[hs] |
| AMEX60DD010897 | MHC[nr] |
| AMEX60DDU001001835 | AMEX60DDU001001835 |
| AMEX60DDU001038711 | LOC112543511[nr] |
| AMEX60DD001671 | AMEX60DD001671 |
| AMEX60DD012932 | AMEX60DD012932 |
| AMEX60DD014201 | AMEX60DD014201 |
| AMEX60DD015467 | AMEX60DD015467 |
| AMEX60DD016764 | AMEX60DD016764 |
| AMEX60DDU001003493 | AMEX60DDU001003493 |
| AMEX60DD002581 | LETM2 |
| AMEX60DD037427 | GPR101 |
| AMEX60DD042206 | DIMT1 |
| AMEX60DDU001021602 | AMEX60DDU001021602 |
| AMEX60DD046249 | HSPA12B |
| AMEX60DD034067 | ROHU_026682[nr] |
| AMEX60DDU001016777 | LOC115084588[nr] |
| AMEX60DD051082 | AMEX60DD051082 |
| AMEX60DD013628 | LOC115097542[nr]\|CFD[hs] |
| AMEX60DDU001029482 | AMEX60DDU001029482 |
| AMEX60DDU001016797 | AMEX60DDU001016797 |
| AMEX60DD015176 | LOC115097463[nr] |
| AMEX60DD018662 | ACBD6 |
| AMEX60DDU001034140 | LOC106731944[nr] |
| AMEX60DD039139 | NDUFB5 |
| AMEX60DDU001027004 | AMEX60DDU001027004 |
| AMEX60DD002199 | KIF1A |
| AMEX60DDU001021932 | AMEX60DDU001021932 |
| AMEX60DDU001002689 | AMEX60DDU001002689 |
| AMEX60DD036329 | SLC4A1AP |
| AMEX60DDU001009009 | AMEX60DDU001009009 |
| AMEX60DD050693 | EGFL7 |
| AMEX60DD043981 | UBA6 |
| AMEX60DDU001031845 | AMEX60DDU001031845 |
| AMEX60DD009990 | AMEX60DD009990 |
| AMEX60DD003527 | LRRK1 |
| AMEX60DDU001038716 | AMEX60DDU001038716 |
| AMEX60DD040153 | MTERF3 |
| AMEX60DD020407 | TMEM204 |
| AMEX60DD026547 | ZGC:153867[nr]\|MYL6[hs] |
| AMEX60DD003947 | MAN2C1 |
| AMEX60DDU001002144 | LOC112543511[nr] |
| AMEX60DDU001013572 | LOC102461666[nr] |
| AMEX60DDU001003960 | LOC102444972[nr] |

| | |
| --- | --- |
| AMEX60DDU001000548 | AMEX60DDU001000548 |
| AMEX60DD056136 | AMEX60DD056136 |
| AMEX60DDU001034401 | AMEX60DDU001034401 |
| AMEX60DD011086 | AMEX60DD011086 |
| AMEX60DDU001021835 | AMEX60DDU001021835 |
| AMEX60DDU001027483 | LOC108717197[nr] |
| AMEX60DDU001039643 | AMEX60DDU001039643 |
| AMEX60DDU001035512 | AMEX60DDU001035512 |
| AMEX60DD012527 | AMEX60DD012527 |
| AMEX60DDU001027024 | AMEX60DDU001027024 |
| AMEX60DD017302 | TEAD4[nr]\|TEAD1[hs] |
| AMEX60DD019358 | AMEX60DD019358 |
| AMEX60DD021797 | ARHGAP12[hs] |
| AMEX60DDU001009097 | AMEX60DDU001009097 |
| AMEX60DDU001037983 | AMEX60DDU001037983 |
| AMEX60DD013438 | ALOX12[nr]\|ALOX5[hs] |
| AMEX60DDU001036517 | AMEX60DDU001036517 |
| AMEX60DDU001003694 | D4764_09G0009520[nr] |
| AMEX60DDU001019400 | AMEX60DDU001019400 |
| AMEX60DDU001026341 | LOC104951079[nr] |
| AMEX60DDU001001419 | AMEX60DDU001001419 |
| AMEX60DD053423 | AMEX60DD053423 |
| AMEX60DD044807 | ROHU_004494[nr]\|NYNRIN[hs] |
| AMEX60DDU001031255 | AMEX60DDU001031255 |
| AMEX60DD043976 | AMEX60DD043976 |
| AMEX60DD047776 | RGN |
| AMEX60DD011055 | BAG5 |
| AMEX60DD000578 | AMEX60DD000578 |
| AMEX60DDU001019947 | AMEX60DDU001019947 |
| AMEX60DD011893 | SLC8A3 |
| AMEX60DDU001041940 | AMEX60DDU001041940 |
| AMEX60DDU001033145 | AMEX60DDU001033145 |
| AMEX60DD038743 | SRD5A1 |
| AMEX60DD012830 | PPP1R35 |
| AMEX60DDU001040494 | AMEX60DDU001040494 |
| AMEX60DDU001004145 | AMEX60DDU001004145 |
| AMEX60DDU001011318 | AMEX60DDU001011318 |
| AMEX60DDU001033328 | AMEX60DDU001033328 |
| AMEX60DDU001004067 | DKK4 |
| AMEX60DDU001000873 | AMEX60DDU001000873 |
| AMEX60DD034833 | LOC101166204[nr] |
| AMEX60DD054245 | STX1A[nr] |
| AMEX60DD005842 | YRDC.L[nr]\|YRDC[hs] |
| AMEX60DDU001022525 | AMEX60DDU001022525 |
| AMEX60DDU001036054 | AMEX60DDU001036054 |

| | |
|---|---|
| AMEX60DDU001031184 | AMEX60DDU001031184 |
| AMEX60DDU001035867 | AMEX60DDU001035867 |
| AMEX60DDU001034550 | AMEX60DDU001034550 |
| AMEX60DDU001035245 | AMEX60DDU001035245 |
| AMEX60DD015387 | CA7[nr] |
| AMEX60DDU001011204 | AMEX60DDU001011204 |
| AMEX60DD031819 | AMEX60DD031819 |
| AMEX60DDU001017838 | AMEX60DDU001017838 |
| AMEX60DD055641 | AMEX60DD055641 |
| AMEX60DDU001038258 | PARPI_0001372[nr]\|RTL1[hs] |
| AMEX60DD049576 | LOC102445870[nr]\|CEP295[hs] |
| AMEX60DD018492 | AMEX60DD018492 |
| AMEX60DDU001032877 | DPX16_9931[nr] |
| AMEX60DD033801 | CGA[hs] |
| AMEX60DDU001005779 | AMEX60DDU001005779 |
| AMEX60DDU001018233 | AMEX60DDU001018233 |
| AMEX60DD055292 | ETFRF1 |
| AMEX60DDU001039205 | LOC106731944[nr] |
| AMEX60DD024037 | ACAD9[hs] |
| AMEX60DD035081 | SCCPDH |
| AMEX60DDU001029271 | AMEX60DDU001029271 |
| AMEX60DDU001041220 | AMEX60DDU001041220 |
| AMEX60DD019261 | LRRIQ3[nr] |
| AMEX60DD023517 | IRAK2 |
| AMEX60DDU001000822 | LOC108802350[nr]\|PIEZO2[hs] |
| AMEX60DDU001000893 | AMEX60DDU001000893 |
| AMEX60DDU001040789 | AMEX60DDU001040789 |
| AMEX60DD002047 | TRPC1[hs] |
| AMEX60DDU001036745 | AMEX60DDU001036745 |
| AMEX60DDU001022730 | AMEX60DDU001022730 |
| AMEX60DDU001009570 | LOC113480136[nr]\|RPL36A[hs] |
| AMEX60DD056683 | AMEX60DD056683 |
| AMEX60DDU001010257 | AMEX60DDU001010257 |
| AMEX60DD004962 | FIBIN |
| AMEX60DD044897 | BBS7 |
| AMEX60DDU001023938 | AMEX60DDU001023938 |
| AMEX60DD027207 | PLAGL2 |
| AMEX60DDU001037701 | AMEX60DDU001037701 |
| AMEX60DD044696 | AMEX60DD044696 |
| AMEX60DDU001003655 | LOC106903790[nr] |
| AMEX60DDU001025735 | AMEX60DDU001025735 |
| AMEX60DD050959 | AMEX60DD050959 |
| AMEX60DD022812 | BTD |
| AMEX60DDU001028182 | AMEX60DDU001028182 |
| AMEX60DDU001029988 | XELAEV_18003999MG[nr] |

| | |
|---|---|
| AMEX60DD049084 | LACC1 |
| AMEX60DD017611 | AMEX60DD017611 |
| AMEX60DD056365 | D4764_06G0002140[nr]\|GLB1[hs] |
| AMEX60DD010237 | SOCS7 |
| AMEX60DDU001039313 | AMEX60DDU001039313 |
| AMEX60DDU001004322 | AMEX60DDU001004322 |
| AMEX60DD010344 | MSL1 |
| AMEX60DDU001019633 | AMEX60DDU001019633 |
| AMEX60DD015692 | PEAR1 |
| AMEX60DD000818 | AMEX60DD000818 |
| AMEX60DDU001026848 | AMEX60DDU001026848 |
| AMEX60DD023745 | APPL1 |
| AMEX60DDU001037073 | AMEX60DDU001037073 |
| AMEX60DD015177 | AMEX60DD015177 |
| AMEX60DDU001036222 | AMEX60DDU001036222 |
| AMEX60DD028473 | LOC115094245[nr] |
| AMEX60DDU001017433 | AMEX60DDU001017433 |
| AMEX60DDU001027038 | AMEX60DDU001027038 |
| AMEX60DDU001032228 | AMEX60DDU001032228 |
| AMEX60DD014573 | LONP1 |
| AMEX60DD030290 | PTTG1 |
| AMEX60DD027958 | RPUSD4 |
| AMEX60DDU001018674 | AMEX60DDU001018674 |
| AMEX60DDU001016533 | AMEX60DDU001016533 |
| AMEX60DDU001001501 | AMEX60DDU001001501 |
| AMEX60DDU001020903 | AMEX60DDU001020903 |
| AMEX60DDU001002678 | E1301_TTI005140[nr] |
| AMEX60DD004832 | DUI87_25391[nr]\|TEAD1[hs] |
| AMEX60DD029939 | PMEL.L[nr]\|PMEL[hs] |
| AMEX60DDU001037143 | ROHU_001488[nr] |
| AMEX60DDU001000667 | AMEX60DDU001000667 |
| AMEX60DDU001034973 | AMEX60DDU001034973 |
| AMEX60DD051799 | DDX21 |
| AMEX60DD029855 | GPD1 |
| AMEX60DD021514 | AMEX60DD021514 |
| AMEX60DD018131 | NECTIN2[nr]\|NECTIN1[hs] |
| AMEX60DD024564 | AMEX60DD024564 |
| AMEX60DDU001004731 | UY3_00202[nr] |
| AMEX60DDU001012301 | AMEX60DDU001012301 |
| AMEX60DDU001004327 | AMEX60DDU001004327 |
| AMEX60DDU001020472 | AMEX60DDU001020472 |
| AMEX60DDU001016415 | AMEX60DDU001016415 |
| AMEX60DD036625 | AMEX60DD036625 |
| AMEX60DDU001037510 | LOC112151066[nr] |
| AMEX60DD007458 | IDS |

| | |
|---|---|
| AMEX60DD015226 | C7H16ORF46[nr]\|C16ORF46[hs] |
| AMEX60DDU001040767 | AMEX60DDU001040767 |
| AMEX60DDU001017063 | HLA-B[hs] |
| AMEX60DD030154 | DR999_PMT07390[nr]\|HMGXB3[hs] |
| AMEX60DD008120 | FBH1 |
| AMEX60DD008486 | LOC100333986[nr]\|ZNF613[hs] |
| AMEX60DDU001027137 | AMEX60DDU001027137 |
| AMEX60DDU001032085 | AMEX60DDU001032085 |
| AMEX60DD002606 | LOC107385082[nr] |
| AMEX60DD042820 | LOC107385082[nr] |
| AMEX60DDU001030347 | AMEX60DDU001030347 |
| AMEX60DD040940 | AMEX60DD040940 |
| AMEX60DD052412 | CXCL12 |
| AMEX60DDU001010418 | ARMC2 |
| AMEX60DDU001000160 | AMEX60DDU001000160 |
| AMEX60DDU001017287 | AMEX60DDU001017287 |
| AMEX60DDU001018720 | AMEX60DDU001018720 |
| AMEX60DD019846 | AMEX60DD019846 |
| AMEX60DD031595 | CYP4F22[hs] |
| AMEX60DDU001036823 | AMEX60DDU001036823 |
| AMEX60DDU001006262 | AMEX60DDU001006262 |
| AMEX60DD004273 | BLM.S[nr]\|BLM[hs] |
| AMEX60DDU001020863 | AMEX60DDU001020863 |
| AMEX60DD044309 | EPR50_G00163500[nr]\|PIGY[hs] |
| AMEX60DD055646 | UBR3 |
| AMEX60DD030735 | AMEX60DD030735 |
| AMEX60DDU001020024 | LOC105357518[nr]\|LOC105373926[hs] |
| AMEX60DDU001025987 | AMEX60DDU001025987 |
| AMEX60DDU001006631 | LOC115381268[nr] |
| AMEX60DD020510 | ROHU_007131[nr] |
| AMEX60DD021726 | ROHU_007131[nr] |
| AMEX60DD027839 | ROHU_007131[nr] |
| AMEX60DDU001020891 | AMEX60DDU001020891 |
| AMEX60DD000920 | LOC102356815[nr]\|OAS3[hs] |
| AMEX60DD002426 | AMEX60DD002426 |
| AMEX60DD056764 | LOC110199971[nr]\|ZNF436[hs] |
| AMEX60DD009515 | LOC114642343[nr]\|NRN1[hs] |
| AMEX60DDU001035768 | LOC106702273[nr] |
| AMEX60DD036358 | SAYSD1 |
| AMEX60DD021140 | LOC115463464[nr]\|ARHGEF3[hs] |
| AMEX60DDU001037923 | AMEX60DDU001037923 |
| AMEX60DDU001030869 | AMEX60DDU001030869 |
| AMEX60DDU001001246 | AMEX60DDU001001246 |
| AMEX60DD044465 | LOC108787626[nr]\|PTGR1[hs] |
| AMEX60DD010560 | AMEX60DD010560 |

| | |
| --- | --- |
| AMEX60DD048504 | RAB9A |
| AMEX60DD033113 | LOC113837993[nr] |
| AMEX60DDU001029258 | AMEX60DDU001029258 |
| AMEX60DDU001020563 | AMEX60DDU001020563 |
| AMEX60DD041478 | LOC115464520[nr]\|CASR[hs] |
| AMEX60DDU001042219 | LOC115437424[nr] |
| AMEX60DD021948 | AB205_0090470[nr]\|HOXB4[hs] |
| AMEX60DDU001005519 | IP6K3[nr] |
| AMEX60DD016922 | IGSF8 |
| AMEX60DDU001026257 | LOC115354547[nr] |
| AMEX60DDU001020293 | LOC109085450[nr] |
| AMEX60DDU001005846 | CCDC88A |
| AMEX60DD010853 | AMEX60DD010853 |
| AMEX60DDU001011262 | MRPL9 |
| AMEX60DD003202 | GMNC |
| AMEX60DDU001036253 | AMEX60DDU001036253 |
| AMEX60DD008821 | PI16 |
| AMEX60DD023222 | OGG1[nr] |
| AMEX60DD035738 | N/A |
| AMEX60DD012560 | LOC112579594[nr] |
| AMEX60DDU001037908 | AMEX60DDU001037908 |
| AMEX60DD011946 | TYRO3 |
| AMEX60DDU001027005 | AMEX60DDU001027005 |
| AMEX60DDU001002003 | DEDD |
| AMEX60DDU001029365 | AMEX60DDU001029365 |
| AMEX60DD030944 | LOC115073442[nr] |
| AMEX60DD004990 | ANO5 |
| AMEX60DD002028 | TFDP2 |
| AMEX60DD027975 | DR999_PMT19168[nr]\|RNF40[hs] |
| AMEX60DDU001039642 | AMEX60DDU001039642 |
| AMEX60DDU001029360 | PARPI_0013120[nr] |
| AMEX60DDU001031620 | AMEX60DDU001031620 |
| AMEX60DDU001003495 | AMEX60DDU001003495 |
| AMEX60DDU001007566 | AMEX60DDU001007566 |
| AMEX60DDU001002932 | AMEX60DDU001002932 |
| AMEX60DDU001033448 | AMEX60DDU001033448 |
| AMEX60DD032334 | LOC115825445[nr] |
| AMEX60DDU001025970 | AMEX60DDU001025970 |
| AMEX60DDU001009392 | AMEX60DDU001009392 |
| AMEX60DDU001036589 | AMEX60DDU001036589 |
| AMEX60DD048979 | KBTBD7.S[nr]\|KBTBD7[hs] |
| AMEX60DD043446 | KIAA2026 |
| AMEX60DD036185 | LOC102461666[nr] |
| AMEX60DD024301 | PAK4[nr]\|PAK5[hs] |
| AMEX60DD023723 | LOC114068537[nr]\|CACNA2D3[hs] |

| | |
|---|---|
| AMEX60DD012569 | SPEN[nr] |
| AMEX60DDU001016823 | LOC115371064[nr] |
| AMEX60DDU001002086 | AMEX60DDU001002086 |
| AMEX60DD053342 | TDRD10[hs] |
| AMEX60DDU001024362 | AMEX60DDU001024362 |
| AMEX60DD024807 | PPP1R37 |
| AMEX60DDU001007991 | E1301_TTI003913[nr]\|UNKNOWN[hs] |
| AMEX60DDU001028523 | AMEX60DDU001028523 |
| AMEX60DDU001012503 | LOC114645493[nr]\|FLJ45337[hs] |
| AMEX60DD024442 | NOP53 |
| AMEX60DDU001039412 | AMEX60DDU001039412 |
| AMEX60DDU001018304 | AMEX60DDU001018304 |
| AMEX60DDU001002632 | AMEX60DDU001002632 |
| AMEX60DDU001019546 | D9C73_027967[nr] |
| AMEX60DDU001030950 | AMEX60DDU001030950 |
| AMEX60DDU001012348 | SRCIN1[nr] |
| AMEX60DD012208 | AMEX60DD012208 |
| AMEX60DDU001019985 | AMEX60DDU001019985 |
| AMEX60DDU001003082 | LOC102461666[nr] |
| AMEX60DDU001003502 | AMEX60DDU001003502 |
| AMEX60DD025453 | KDM5C |
| AMEX60DD047569 | ATG3 |
| AMEX60DD038847 | AMEX60DD038847 |
| AMEX60DDU001039859 | AB205_0017970[nr] |
| AMEX60DDU001023459 | AMEX60DDU001023459 |
| AMEX60DDU001011173 | AMEX60DDU001011173 |
| AMEX60DDU001029068 | AMEX60DDU001029068 |
| AMEX60DD021856 | YME1L1 |
| AMEX60DD028198 | AMEX60DD028198 |
| AMEX60DD039402 | LDLRAD4 |
| AMEX60DD051273 | AMEX60DD051273 |
| AMEX60DDU001023848 | UY3_00202[nr] |
| AMEX60DDU001029371 | XELAEV_18023478MG[nr] |
| AMEX60DD055985 | LYPD1 |
| AMEX60DD024925 | LOC105942740[nr] |
| AMEX60DD047649 | DPX16_23792[nr] |
| AMEX60DD039803 | NKAIN3[nr] |
| AMEX60DD028608 | LOC113837993[nr] |
| AMEX60DD056356 | H920_03871[nr]\|TUBA1A[hs] |
| AMEX60DD019801 | POMGNT1 |
| AMEX60DDU001039937 | AMEX60DDU001039937 |
| AMEX60DD041378 | AMEX60DD041378 |
| AMEX60DDU001035175 | AMEX60DDU001035175 |
| AMEX60DD038545 | RPS26[nr] |
| AMEX60DDU001005862 | AMEX60DDU001005862 |

| | |
| --- | --- |
| AMEX60DDU001035327 | AMEX60DDU001035327 |
| AMEX60DDU001032916 | AMEX60DDU001032916 |
| AMEX60DD051335 | PEX10 |
| AMEX60DD054394 | RASL10B |
| AMEX60DDU001038152 | AMEX60DDU001038152 |
| AMEX60DD054485 | TAF15 |
| AMEX60DDU001010593 | LOC115396492[nr] |
| AMEX60DDU001027245 | LOC112546540[nr] |
| AMEX60DD014892 | LOC115078875[nr]\|SMAD6[hs] |
| AMEX60DDU001020862 | NFRKB |
| AMEX60DDU001038301 | AMEX60DDU001038301 |
| AMEX60DDU001030473 | ROHU_031805[nr] |
| AMEX60DDU001039369 | AMEX60DDU001039369 |
| AMEX60DD003369 | CKMT1[nr]\|CKMT1B[hs] |
| AMEX60DD018440 | KIFAP3 |
| AMEX60DDU001006634 | LOC105357518[nr] |
| AMEX60DD007043 | AMEX60DD007043 |
| AMEX60DDU001018659 | AMEX60DDU001018659 |
| AMEX60DDU001031123 | AMEX60DDU001031123 |
| AMEX60DDU001022809 | UY3_09865[nr] |
| AMEX60DD037043 | LOC115474923[nr]\|FLT1[hs] |
| AMEX60DD022681 | ASZ78_008664[nr]\|AZI2[hs] |
| AMEX60DD011977 | MIDEAS |
| AMEX60DD025659 | AMEX60DD025659 |
| AMEX60DD042254 | LOC103062514[nr]\|ERBIN[hs] |
| AMEX60DDU001012373 | LOC104941300[nr]\|KIAA1586[hs] |
| AMEX60DD028723 | ERGIC1 |
| AMEX60DDU001031788 | AMEX60DDU001031788 |
| AMEX60DD009654 | AMEX60DD009654 |
| AMEX60DDU001024886 | AMEX60DDU001024886 |
| AMEX60DDU001039647 | AMEX60DDU001039647 |
| AMEX60DD015002 | S100A13[nr] |
| AMEX60DDU001024590 | AMEX60DDU001024590 |
| AMEX60DD040006 | AMEX60DD040006 |
| AMEX60DDU001011686 | TGFB3 |
| AMEX60DDU001012712 | AMEX60DDU001012712 |
| AMEX60DD024059 | AMEX60DD024059 |
| AMEX60DD024803 | RELB |
| AMEX60DD021081 | LOC107298083[nr] |
| AMEX60DDU001032621 | AMEX60DDU001032621 |
| AMEX60DD006250 | MEIG1[nr] |
| AMEX60DDU001012700 | AMEX60DDU001012700 |
| AMEX60DDU001019136 | AMEX60DDU001019136 |
| AMEX60DD004903 | AMEX60DD004903 |
| AMEX60DDU001017388 | GSONMT00075035001[nr] |

| | |
|---|---|
| AMEX60DDU001032761 | AMEX60DDU001032761 |
| AMEX60DD033826 | SLC35A1 |
| AMEX60DD049327 | MIPEP |
| AMEX60DDU001034872 | AMEX60DDU001034872 |
| AMEX60DDU001020647 | AMEX60DDU001020647 |
| AMEX60DDU001035270 | AMEX60DDU001035270 |
| AMEX60DD033116 | AMEX60DD033116 |
| AMEX60DDU001029544 | AMEX60DDU001029544 |
| AMEX60DDU001019237 | AMEX60DDU001019237 |
| AMEX60DDU001030434 | AMEX60DDU001030434 |
| AMEX60DDU001031103 | AMEX60DDU001031103 |
| AMEX60DDU001017729 | AMEX60DDU001017729 |
| AMEX60DD028075 | LOC115094268[nr]\|ZNF300[hs] |
| AMEX60DDU001041256 | AMEX60DDU001041256 |
| AMEX60DDU001041109 | AMEX60DDU001041109 |
| AMEX60DD007810 | AMEX60DD007810 |
| AMEX60DDU001022392 | AMEX60DDU001022392 |
| AMEX60DDU001025787 | AMEX60DDU001025787 |
| AMEX60DD000646 | RNF34 |
| AMEX60DD042801 | CDO1 |
| AMEX60DD056277 | SLC11A1 |
| AMEX60DDU001006769 | LOC115472078[nr]\|SSUH2[hs] |
| AMEX60DDU001012629 | AMEX60DDU001012629 |
| AMEX60DDU001012836 | LOC106594385[nr]\|ZNF614[hs] |
| AMEX60DDU001012509 | AMEX60DDU001012509 |
| AMEX60DD009851 | DCAKD |
| AMEX60DDU001019231 | AMEX60DDU001019231 |
| AMEX60DDU001011212 | LOC112547415[nr] |
| AMEX60DD048086 | LOC503325[nr] |
| AMEX60DDU001029173 | AMEX60DDU001029173 |
| AMEX60DDU001015445 | AMEX60DDU001015445 |
| AMEX60DD047219 | CBR1.1[nr]\|CBR1[hs] |
| AMEX60DDU001001890 | LOC106733090[nr] |
| AMEX60DDU001021029 | AMEX60DDU001021029 |
| AMEX60DD038285 | DR999_PMT07893[nr]\|PPP1R3G[hs] |
| AMEX60DDU001010121 | LOC112543511[nr] |
| AMEX60DD056214 | RPL37A |
| AMEX60DD051255 | AMEX60DD051255 |
| AMEX60DD007406 | LOC101716659[nr] |
| AMEX60DDU001016487 | D9C73_028124[nr] |
| AMEX60DD002708 | YEATS2 |
| AMEX60DDU001028711 | AMEX60DDU001028711 |
| AMEX60DDU001011829 | LOC114021760[nr]\|LOC105373926[hs] |
| AMEX60DDU001001642 | AMEX60DDU001001642 |
| AMEX60DDU001041733 | AMEX60DDU001041733 |

| | |
|---|---|
| AMEX60DDU001034862 | AMEX60DDU001034862 |
| AMEX60DD039736 | LOC787404[nr]\|RPS20[hs] |
| AMEX60DD053399 | FAM53B |
| AMEX60DDU001012055 | PARPI_0010196[nr] |
| AMEX60DDU001028789 | AMEX60DDU001028789 |
| AMEX60DD016286 | LOC108792107[nr]\|CPT1A[hs] |
| AMEX60DD015843 | MBTPS1 |
| AMEX60DDU001004833 | LOC100494007[nr]\|KCNV2[hs] |
| AMEX60DD029726 | AMEX60DD029726 |
| AMEX60DD009073 | PPP1R15B |
| AMEX60DDU001011672 | AMEX60DDU001011672 |
| AMEX60DD040430 | AMEX60DD040430 |
| AMEX60DDU001031566 | AMEX60DDU001031566 |
| AMEX60DDU001015252 | LOC115424882[nr] |
| AMEX60DDU001018413 | AMEX60DDU001018413 |
| AMEX60DD014254 | AMEX60DD014254 |
| AMEX60DDU001023266 | AMEX60DDU001023266 |
| AMEX60DD034481 | DR999_PMT15185[nr]\|APMAP[hs] |
| AMEX60DDU001011479 | AMEX60DDU001011479 |
| AMEX60DDU001039577 | AMEX60DDU001039577 |
| AMEX60DDU001000870 | LOC106733090[nr] |
| AMEX60DDU001024669 | AMEX60DDU001024669 |
| AMEX60DDU001011994 | AMEX60DDU001011994 |
| AMEX60DD003225 | AMEX60DD003225 |
| AMEX60DDU001014715 | AMEX60DDU001014715 |
| AMEX60DDU001039511 | LOC110439405[nr] |
| AMEX60DD024891 | OPA3 |
| AMEX60DDU001022275 | AMEX60DDU001022275 |
| AMEX60DD043102 | RFX3 |
| AMEX60DD000655 | IFT81 |
| AMEX60DD010293 | CDK12 |
| AMEX60DDU001007742 | AMEX60DDU001007742 |
| AMEX60DDU001012781 | AMEX60DDU001012781 |
| AMEX60DDU001034592 | AMEX60DDU001034592 |
| AMEX60DD000499 | RNF10 |
| AMEX60DD040362 | AMEX60DD040362 |
| AMEX60DD043385 | LOC103558500[nr]\|ADAMTSL1[hs] |
| AMEX60DD044560 | AMEX60DD044560 |
| AMEX60DDU001000570 | CCNK |
| AMEX60DDU001036827 | LOC112543511[nr] |
| AMEX60DDU001005880 | AMEX60DDU001005880 |
| AMEX60DDU001012411 | AMEX60DDU001012411 |
| AMEX60DD011728 | DNAAF2 |
| AMEX60DD039835 | AMEX60DD039835 |
| AMEX60DDU001039051 | AMEX60DDU001039051 |

| | |
|---|---|
| AMEX60DDU001030571 | AMEX60DDU001030571 |
| AMEX60DD031953 | AMEX60DD031953 |
| AMEX60DDU001016899 | DNTS_016476[nr] |
| AMEX60DDU001010560 | AMEX60DDU001010560 |
| AMEX60DD012256 | SLC25A21 |
| AMEX60DD047801 | LOC108792484[nr]\|COA5[hs] |
| AMEX60DDU001037168 | AMEX60DDU001037168 |
| AMEX60DD038947 | AMEX60DD038947 |
| AMEX60DDU001008031 | LOC112545658[nr] |
| AMEX60DD001607 | AMEX60DD001607 |
| AMEX60DD008114 | LOC115381268[nr]\|GDI2[hs] |
| AMEX60DD014227 | LOC111947684[nr]\|CTSV[hs] |
| AMEX60DD009829 | TMEM106A |
| AMEX60DD052529 | ATAD1 |
| AMEX60DDU001008727 | AMEX60DDU001008727 |
| AMEX60DD000877 | AMEX60DD000877 |
| AMEX60DD054159 | AMEX60DD054159 |
| AMEX60DDU001000938 | AMEX60DDU001000938 |
| AMEX60DD045718 | AMEX60DD045718 |
| AMEX60DD033843 | LOC104634398[nr] |
| AMEX60DD048144 | AMEX60DD048144 |
| AMEX60DDU001015359 | XELAEV_18004848MG[nr] |
| AMEX60DD048187 | LOC104030660[nr]\|TM9SF2[hs] |
| AMEX60DDU001024131 | AMEX60DDU001024131 |
| AMEX60DDU001039443 | AMEX60DDU001039443 |
| AMEX60DDU001005311 | AMEX60DDU001005311 |
| AMEX60DD042603 | RFESD |
| AMEX60DD016421 | LOC110390411[nr]\|SSC5D[hs] |
| AMEX60DDU001007811 | AMEX60DDU001007811 |
| AMEX60DDU001014932 | AMEX60DDU001014932 |
| AMEX60DD006593 | AMEX60DD006593 |
| AMEX60DDU001025856 | AMEX60DDU001025856 |
| AMEX60DDU001017637 | AMEX60DDU001017637 |
| AMEX60DD038239 | LOC111606693[nr] |
| AMEX60DD023706 | LOC112547415[nr] |
| AMEX60DDU001030342 | AMEX60DDU001030342 |
| AMEX60DD003625 | TJP1 |
| AMEX60DD041801 | AMEX60DD041801 |
| AMEX60DDU001039810 | AMEX60DDU001039810 |
| AMEX60DDU001002780 | AMEX60DDU001002780 |
| AMEX60DDU001012679 | AMEX60DDU001012679 |
| AMEX60DD011404 | PAPOLA |
| AMEX60DD003738 | AMEX60DD003738 |
| AMEX60DD027088 | STMN3 |
| AMEX60DDU001010556 | AMEX60DDU001010556 |

| | |
|---|---|
| AMEX60DDU001002703 | MRPL47 |
| AMEX60DDU001000839 | AMEX60DDU001000839 |
| AMEX60DD043992 | ZCCHC7 |
| AMEX60DDU001040547 | LOC112543511[nr] |
| AMEX60DDU001012377 | AMEX60DDU001012377 |
| AMEX60DDU001004107 | LOC112547415[nr] |
| AMEX60DD009734 | LOC115074204[nr]\|CYB561[hs] |
| AMEX60DD045459 | PDGFRL |
| AMEX60DD003003 | AMEX60DD003003 |
| AMEX60DDU001037429 | AMEX60DDU001037429 |
| AMEX60DDU001040638 | SIAH3 |
| AMEX60DDU001022914 | AMEX60DDU001022914 |
| AMEX60DDU001019061 | AMEX60DDU001019061 |
| AMEX60DD050378 | FIBCD1 |
| AMEX60DDU001036927 | AMEX60DDU001036927 |
| AMEX60DD037673 | LOC106702273[nr]\|LOC105377641[hs] |
| AMEX60DDU001037086 | AMEX60DDU001037086 |
| AMEX60DD033428 | AMEX60DD033428 |
| AMEX60DD000192 | AMEX60DD000192 |
| AMEX60DD020412 | XB5829846.L[PROVISIONAL:MFSD1][nr]\|MFSD1[hs] |
| AMEX60DDU001029611 | PARPI_0027357[nr] |
| AMEX60DDU001038577 | AMEX60DDU001038577 |
| AMEX60DD024287 | DR999_PMT19261[nr]\|NFKBIB[hs] |
| AMEX60DDU001025142 | AMEX60DDU001025142 |
| AMEX60DD004658 | AMEX60DD004658 |
| AMEX60DDU001003914 | AMEX60DDU001003914 |
| AMEX60DD001625 | AMEX60DD001625 |
| AMEX60DD029090 | TTC26 |
| AMEX60DD027893 | B4GALT7 |
| AMEX60DDU001004707 | LOC106703602[nr] |
| AMEX60DDU001035505 | AMEX60DDU001035505 |
| AMEX60DD012368 | AMEX60DD012368 |
| AMEX60DD028314 | AMEX60DD028314 |
| AMEX60DD031847 | LOC115466075[nr]\|C3[hs] |
| AMEX60DD042295 | SERINC5 |
| AMEX60DDU001016076 | AMEX60DDU001016076 |
| AMEX60DD007903 | AMEX60DD007903 |
| AMEX60DDU001028556 | AMEX60DDU001028556 |
| AMEX60DD023886 | KBTBD8 |
| AMEX60DDU001018685 | CCDC57[nr] |
| AMEX60DD046553 | AMEX60DD046553 |
| AMEX60DD040464 | AMEX60DD040464 |
| AMEX60DD044928 | AMEX60DD044928 |
| AMEX60DD045142 | AMEX60DD045142 |
| AMEX60DD041700 | HDHD2.L[nr]\|HDHD2[hs] |

| | |
|---|---|
| AMEX60DDU001022955 | AMEX60DDU001022955 |
| AMEX60DD050300 | AMEX60DD050300 |
| AMEX60DD047173 | AMEX60DD047173 |
| AMEX60DDU001018972 | AMEX60DDU001018972 |
| AMEX60DDU001033487 | AMEX60DDU001033487 |
| AMEX60DD006485 | AMEX60DD006485 |
| AMEX60DDU001027419 | AMEX60DDU001027419 |
| AMEX60DD036459 | ZFP318[nr]\|ZNF318[hs] |
| AMEX60DDU001011095 | LOC115395558[nr] |
| AMEX60DDU001010189 | AMEX60DDU001010189 |
| AMEX60DD031637 | NOTCH3 |
| AMEX60DDU001003374 | AMEX60DDU001003374 |
| AMEX60DD020870 | AMEX60DD020870 |
| AMEX60DD014679 | MARCHF2 |
| AMEX60DD005860 | AMEX60DD005860 |
| AMEX60DDU001023711 | AMEX60DDU001023711 |
| AMEX60DDU001020941 | LOC115088534[nr]\|HARBI1[hs] |
| AMEX60DD007967 | AMEX60DD007967 |
| AMEX60DD049202 | CCDC169 |
| AMEX60DDU001017897 | AMEX60DDU001017897 |
| AMEX60DD003789 | LOC102945251[nr]\|CHRNA7[hs] |
| AMEX60DD044501 | HADH |
| AMEX60DDU001028238 | LOC112543511[nr] |
| AMEX60DDU001018920 | AMEX60DDU001018920 |
| AMEX60DDU001000034 | LOC111946802[nr] |
| AMEX60DDU001010747 | AMEX60DDU001010747 |
| AMEX60DDU001027873 | AMEX60DDU001027873 |
| AMEX60DD046556 | AMEX60DD046556 |
| AMEX60DD029568 | PFDN5 |
| AMEX60DD051418 | AMEX60DD051418 |
| AMEX60DDU001039105 | AMEX60DDU001039105 |
| AMEX60DDU001014193 | LOC115088534[nr] |
| AMEX60DDU001001244 | AMEX60DDU001001244 |
| AMEX60DDU001033995 | DR999_PMT24047[nr]\|PRRC2A[hs] |
| AMEX60DDU001021454 | LOC112547415[nr] |
| AMEX60DD007457 | IDS |
| AMEX60DDU001023636 | AMEX60DDU001023636 |
| AMEX60DDU001017974 | AMEX60DDU001017974 |
| AMEX60DD040188 | VPS13B |
| AMEX60DDU001021741 | AMEX60DDU001021741 |
| AMEX60DDU001000037 | AMEX60DDU001000037 |
| AMEX60DDU001011055 | E1301_TTI020127[nr] |
| AMEX60DDU001020911 | AMEX60DDU001020911 |
| AMEX60DDU001014253 | AMEX60DDU001014253 |
| AMEX60DD002304 | AMEX60DD002304 |

| | |
|---|---|
| AMEX60DDU001009263 | GSONMT00059513001[nr] |
| AMEX60DDU001003973 | AMEX60DDU001003973 |
| AMEX60DDU001005810 | AMEX60DDU001005810 |
| AMEX60DD005337 | MTCH2 |
| AMEX60DDU001009447 | AMEX60DDU001009447 |
| AMEX60DDU001037690 | AMEX60DDU001037690 |
| AMEX60DDU001040535 | GSONMT00047382001[nr] |
| AMEX60DDU001022384 | AMEX60DDU001022384 |
| AMEX60DD015873 | LOC115472519[nr] |
| AMEX60DD046500 | RTKN |
| AMEX60DDU001041146 | AMEX60DDU001041146 |
| AMEX60DDU001003367 | AMEX60DDU001003367 |
| AMEX60DD020539 | AMEX60DD020539 |
| AMEX60DDU001007977 | AMEX60DDU001007977 |
| AMEX60DDU001024569 | AMEX60DDU001024569 |
| AMEX60DD034430 | AMEX60DD034430 |
| AMEX60DD029897 | AMEX60DD029897 |
| AMEX60DDU001015699 | AMEX60DDU001015699 |
| AMEX60DDU001000127 | LOC104963621[nr] |
| AMEX60DD040680 | ZC3H3 |
| AMEX60DDU001037994 | AMEX60DDU001037994 |
| AMEX60DDU001004276 | AMEX60DDU001004276 |
| AMEX60DDU001032986 | AMEX60DDU001032986 |
| AMEX60DD000463 | AMEX60DD000463 |
| AMEX60DDU001016240 | AMEX60DDU001016240 |
| AMEX60DDU001012987 | AMEX60DDU001012987 |
| AMEX60DDU001038384 | AMEX60DDU001038384 |
| AMEX60DD022870 | CMC4[nr] |
| AMEX60DDU001026175 | AMEX60DDU001026175 |
| AMEX60DD027596 | LOC114842160[nr] |
| AMEX60DD034497 | AMEX60DD034497 |
| AMEX60DD014608 | SLC12A2 |
| AMEX60DDU001036700 | AMEX60DDU001036700 |
| AMEX60DDU001039112 | AMEX60DDU001039112 |
| AMEX60DD032992 | LOC115089817[nr] |
| AMEX60DD048033 | ECRG4 |
| AMEX60DDU001002913 | AMEX60DDU001002913 |
| AMEX60DD035294 | LOC104642514[nr]\|RYR2[hs] |
| AMEX60DD056606 | AMEX60DD056606 |
| AMEX60DD054483 | AMEX60DD054483 |
| AMEX60DD028354 | KIF22 |
| AMEX60DD021570 | KMT2C |
| AMEX60DDU001021089 | AMEX60DDU001021089 |
| AMEX60DDU001032892 | AMEX60DDU001032892 |
| AMEX60DDU001021371 | VMD2[nr] |

| | |
| --- | --- |
| AMEX60DDU001016450 | AMEX60DDU001016450 |
| AMEX60DD034519 | AMEX60DD034519 |
| AMEX60DDU001023789 | AMEX60DDU001023789 |
| AMEX60DD047626 | DDX3X |
| AMEX60DDU001009275 | MRPL43 |
| AMEX60DD009413 | LOC115464552[nr]\|ZNF32[hs] |
| AMEX60DDU001014387 | AMEX60DDU001014387 |
| AMEX60DDU001015672 | AMEX60DDU001015672 |
| AMEX60DDU001021659 | AMEX60DDU001021659 |
| AMEX60DDU001027470 | AMEX60DDU001027470 |
| AMEX60DDU001025786 | AMEX60DDU001025786 |
| AMEX60DD000967 | UQCR10 |
| AMEX60DDU001008440 | AMEX60DDU001008440 |
| AMEX60DDU001002297 | AMEX60DDU001002297 |
| AMEX60DDU001026796 | AMEX60DDU001026796 |
| AMEX60DD008965 | AMEX60DD008965 |
| AMEX60DD011502 | RAD51 |
| AMEX60DD010625 | BAG6 |
| AMEX60DDU001040261 | AMEX60DDU001040261 |
| AMEX60DDU001031823 | AMEX60DDU001031823 |
| AMEX60DD036287 | AMEX60DD036287 |
| AMEX60DD049700 | AMEX60DD049700 |
| AMEX60DDU001020565 | AMEX60DDU001020565 |
| AMEX60DD049717 | GDPD4[nr] |
| AMEX60DDU001003500 | PDC.S[nr]\|PEG10[hs] |
| AMEX60DDU001018082 | LOC102444972[nr] |
| AMEX60DD043564 | AMEX60DD043564 |
| AMEX60DDU001005512 | AMEX60DDU001005512 |
| AMEX60DD041102 | AMEX60DD041102 |
| AMEX60DDU001009415 | AMEX60DDU001009415 |
| AMEX60DD024593 | PRX[nr]\|AHNAK[hs] |
| AMEX60DDU001015034 | AMEX60DDU001015034 |
| AMEX60DDU001023779 | LOC106098505[nr] |
| AMEX60DDU001006602 | AMEX60DDU001006602 |
| AMEX60DD011537 | ANKRD63 |
| AMEX60DDU001001181 | AMEX60DDU001001181 |
| AMEX60DD010727 | DDAH2[nr] |
| AMEX60DDU001034988 | AMEX60DDU001034988 |
| AMEX60DD029406 | LOC115094715[nr] |
| AMEX60DDU001041466 | AMEX60DDU001041466 |
| AMEX60DDU001025883 | AMEX60DDU001025883 |
| AMEX60DD042620 | PCSK1 |
| AMEX60DDU001035590 | AMEX60DDU001035590 |
| AMEX60DD004829 | DR999_PMT20672[nr]\|WIZ[hs] |
| AMEX60DDU001032095 | AMEX60DDU001032095 |

| | |
|---|---|
| AMEX60DD040592 | TRAPPC9 |
| AMEX60DDU001014358 | AMEX60DDU001014358 |
| AMEX60DD034081 | RTN4IP1 |
| AMEX60DD041787 | RAB27B |
| AMEX60DD031093 | TEX2 |
| AMEX60DDU001006728 | AMEX60DDU001006728 |
| AMEX60DDU001002166 | POLA1[hs] |
| AMEX60DDU001023103 | AMEX60DDU001023103 |
| AMEX60DDU001020177 | AMEX60DDU001020177 |
| AMEX60DDU001026884 | LOC115547920[nr] |
| AMEX60DDU001022252 | AMEX60DDU001022252 |
| AMEX60DD043897 | KLHL8 |
| AMEX60DDU001010177 | AMEX60DDU001010177 |
| AMEX60DD018739 | AMEX60DD018739 |
| AMEX60DDU001015536 | DNTS_032827[nr] |
| AMEX60DDU001003804 | AMEX60DDU001003804 |
| AMEX60DD046875 | AMEX60DD046875 |
| AMEX60DDU001022763 | AMEX60DDU001022763 |
| AMEX60DD037593 | BRWD3 |
| AMEX60DDU001010935 | AMEX60DDU001010935 |
| AMEX60DD051475 | TRIM25[nr] |
| AMEX60DDU001029109 | AMEX60DDU001029109 |
| AMEX60DDU001004021 | LOC112547415[nr] |
| AMEX60DDU001022505 | LOC108787430[nr]\|COMT[hs] |
| AMEX60DD001377 | LOC112551351[nr] |
| AMEX60DD043116 | SMARCA2 |
| AMEX60DD019833 | LOC108801333[nr] |
| AMEX60DD023714 | CACNA2D3 |
| AMEX60DDU001014000 | DPX16_3403[nr] |
| AMEX60DDU001031504 | LOC106888461[nr]\|MED27[hs] |
| AMEX60DDU001011345 | LOC115363076[nr] |
| AMEX60DDU001039444 | LOC106008787[nr]\|ZFAT[hs] |
| AMEX60DDU001000241 | AMEX60DDU001000241 |
| AMEX60DDU001041056 | AMEX60DDU001041056 |
| AMEX60DDU001017273 | AMEX60DDU001017273 |
| AMEX60DDU001020269 | D9C73_028124[nr] |
| AMEX60DDU001008166 | AMEX60DDU001008166 |
| AMEX60DDU001016486 | PHYPO_G00144010[nr] |
| AMEX60DDU001022721 | AMEX60DDU001022721 |
| AMEX60DDU001014135 | AMEX60DDU001014135 |
| AMEX60DD018656 | DUI87_14485[nr]\|STX6[hs] |
| AMEX60DD024368 | AMEX60DD024368 |
| AMEX60DD027011 | DV515_00011714[nr]\|PXDN[hs] |
| AMEX60DDU001016090 | AMEX60DDU001016090 |
| AMEX60DDU001024620 | AMEX60DDU001024620 |

| | |
|---|---|
| AMEX60DDU001003358 | AMEX60DDU001003358 |
| AMEX60DDU001013375 | AMEX60DDU001013375 |
| AMEX60DDU001012492 | LOC114595149[nr] |
| AMEX60DD049469 | AMEX60DD049469 |
| AMEX60DD009782 | WDR3[nr] |
| AMEX60DDU001027062 | AMEX60DDU001027062 |
| AMEX60DDU001021550 | AMEX60DDU001021550 |
| AMEX60DDU001000599 | AMEX60DDU001000599 |
| AMEX60DDU001006995 | AMEX60DDU001006995 |
| AMEX60DDU001005837 | LOC108710362[nr] |
| AMEX60DD021473 | AMEX60DD021473 |
| AMEX60DD008230 | XELAEV_18035275MG[nr] |
| AMEX60DDU001021238 | AMEX60DDU001021238 |
| AMEX60DDU001041673 | AMEX60DDU001041673 |
| AMEX60DDU001011025 | LOC112547415[nr] |
| AMEX60DD004620 | TMEM138 |
| AMEX60DD040314 | NUDCD1 |
| AMEX60DD033765 | LOC106594385[nr]\|LOC90346[hs] |
| AMEX60DDU001005981 | AMEX60DDU001005981 |
| AMEX60DDU001037628 | D4764_13G0000250[nr] |
| AMEX60DDU001006934 | AMEX60DDU001006934 |
| AMEX60DDU001002285 | AMEX60DDU001002285 |
| AMEX60DD000997 | GAS2L1 |
| AMEX60DD019234 | AMEX60DD019234 |
| AMEX60DD034722 | DR999_PMT18494[nr]\|ABRA[hs] |
| AMEX60DDU001006378 | DPX16_22896[nr] |
| AMEX60DDU001041183 | AMEX60DDU001041183 |
| AMEX60DDU001019528 | AMEX60DDU001019528 |
| AMEX60DDU001007759 | AMEX60DDU001007759 |
| AMEX60DD035078 | LOC108716218[nr]\|LOC340211[hs] |
| AMEX60DDU001004198 | AMEX60DDU001004198 |
| AMEX60DD021060 | LOC115462392[nr] |
| AMEX60DDU001035370 | E1301_TTI023775[nr] |
| AMEX60DD048353 | LOC108803380[nr]\|ZNF568[hs] |
| AMEX60DD003646 | LOC115075226[nr]\|MYZAP[hs] |
| AMEX60DD017847 | AMEX60DD017847 |
| AMEX60DDU001027540 | PARPI_0011318[nr] |
| AMEX60DDU001031579 | AMEX60DDU001031579 |
| AMEX60DDU001042215 | AMEX60DDU001042215 |
| AMEX60DDU001008229 | AMEX60DDU001008229 |
| AMEX60DDU001039913 | AMEX60DDU001039913 |
| AMEX60DD039157 | AMEX60DD039157 |
| AMEX60DD027560 | LOC107122713[nr]\|KCNB1[hs] |
| AMEX60DDU001037829 | AMEX60DDU001037829 |
| AMEX60DDU001023539 | AMEX60DDU001023539 |

| | |
| --- | --- |
| AMEX60DD037137 | NXT2 |
| AMEX60DD035590 | LOC116061803[nr] |
| AMEX60DD056120 | TFCP2L1 |
| AMEX60DD011967 | AMEX60DD011967 |
| AMEX60DDU001006794 | AMEX60DDU001006794 |
| AMEX60DD049791 | AMEX60DD049791 |
| AMEX60DD047663 | TSPAN7 |
| AMEX60DDU001025881 | MGAT4B |
| AMEX60DDU001010679 | LOC102361187[nr] |
| AMEX60DDU001031509 | DPX16_21124[nr] |
| AMEX60DD023724 | LOC104467741[nr]\|FGD3[hs] |
| AMEX60DDU001006764 | AMEX60DDU001006764 |
| AMEX60DD052229 | AMEX60DD052229 |
| AMEX60DDU001015195 | ASPDH[nr] |
| AMEX60DDU001006715 | AMEX60DDU001006715 |
| AMEX60DD029964 | LOC103062618[nr]\|TUBA1A[hs] |
| AMEX60DDU001038933 | AMEX60DDU001038933 |
| AMEX60DDU001000766 | LOC102461666[nr] |
| AMEX60DDU001025283 | AMEX60DDU001025283 |
| AMEX60DD046922 | LOC101347329[nr]\|FAM162A[hs] |
| AMEX60DD028678 | ACTR5 |
| AMEX60DD041824 | MALT1 |
| AMEX60DD021295 | AMEX60DD021295 |
| AMEX60DD025171 | AMEX60DD025171 |
| AMEX60DDU001005576 | E1301_TTI021299[nr] |
| AMEX60DDU001021401 | AMEX60DDU001021401 |
| AMEX60DDU001009375 | AMEX60DDU001009375 |
| AMEX60DDU001030918 | AMEX60DDU001030918 |
| AMEX60DDU001011949 | LOC111559199[nr] |
| AMEX60DD049359 | CRYL1[nr] |
| AMEX60DDU001038504 | AMEX60DDU001038504 |
| AMEX60DDU001035254 | AMEX60DDU001035254 |
| AMEX60DD023948 | LOC115472284[nr]\|CDK17[hs] |
| AMEX60DDU001039226 | UY3_18610[nr] |
| AMEX60DD045264 | AMEX60DD045264 |
| AMEX60DD001559 | CLDN11 |
| AMEX60DDU001038063 | AMEX60DDU001038063 |
| AMEX60DD013137 | AMEX60DD013137 |
| AMEX60DDU001039847 | AMEX60DDU001039847 |
| AMEX60DDU001041844 | AMEX60DDU001041844 |
| AMEX60DD021234 | AMEX60DD021234 |
| AMEX60DDU001008893 | AMEX60DDU001008893 |
| AMEX60DDU001009682 | IP6K3[nr] |
| AMEX60DDU001002201 | AMEX60DDU001002201 |
| AMEX60DDU001025976 | AMEX60DDU001025976 |

| | |
|---|---|
| AMEX60DDU001004573 | AMEX60DDU001004573 |
| AMEX60DD048981 | MTRF1 |
| AMEX60DD022765 | AMEX60DD022765 |
| AMEX60DDU001017216 | AMEX60DDU001017216 |
| AMEX60DDU001015644 | AMEX60DDU001015644 |
| AMEX60DDU001040105 | AMEX60DDU001040105 |
| AMEX60DD001365 | ELMOD3 |
| AMEX60DDU001018392 | AMEX60DDU001018392 |
| AMEX60DDU001007837 | LOC115083636[nr]\|ZNF268[hs] |
| AMEX60DDU001037684 | AMEX60DDU001037684 |
| AMEX60DDU001007476 | MMAB[nr] |
| AMEX60DD018369 | ROHU_003326[nr] |
| AMEX60DDU001004429 | AMEX60DDU001004429 |
| AMEX60DD021115 | LOC102461666[nr] |
| AMEX60DDU001016428 | LOC115635630[nr] |
| AMEX60DD028876 | AMEX60DD028876 |
| AMEX60DD049407 | LOC104577257[nr]\|C11ORF87[hs] |
| AMEX60DD052828 | MARVELD1 |
| AMEX60DDU001023589 | AMEX60DDU001023589 |
| AMEX60DD019188 | DR999_PMT01712[nr]\|HENMT1[hs] |
| AMEX60DDU001007353 | ORF2P[nr] |
| AMEX60DDU001022164 | AMEX60DDU001022164 |
| AMEX60DD050863 | AMEX60DD050863 |
| AMEX60DDU001024155 | GLYR1 |
| AMEX60DD034703 | ECHDC1 |
| AMEX60DD014554 | RANBP3 |
| AMEX60DDU001025387 | ROHU_007132[nr] |
| AMEX60DDU001000789 | AMEX60DDU001000789 |
| AMEX60DD052382 | D4764_17G0001320[nr] |
| AMEX60DD002390 | AMEX60DD002390 |
| AMEX60DDU001032681 | AMEX60DDU001032681 |
| AMEX60DD035663 | PSME4 |
| AMEX60DD025014 | EIF1AD |
| AMEX60DD008678 | AMEX60DD008678 |
| AMEX60DD047984 | SOWAHC.L[nr]\|SOWAHC[hs] |
| AMEX60DDU001009325 | AMEX60DDU001009325 |
| AMEX60DD034527 | DPY30 |
| AMEX60DDU001039006 | AMEX60DDU001039006 |
| AMEX60DDU001020193 | AMEX60DDU001020193 |
| AMEX60DDU001009103 | LOC115108712[nr] |
| AMEX60DDU001033050 | AMEX60DDU001033050 |
| AMEX60DDU001039146 | AMEX60DDU001039146 |
| AMEX60DD054036 | AMEX60DD054036 |
| AMEX60DDU001017988 | AMEX60DDU001017988 |
| AMEX60DD029421 | LOC115094715[nr]\|ZNF649[hs] |

| | |
|---|---|
| AMEX60DD002416 | LOC114644101[nr] |
| AMEX60DDU001033500 | AMEX60DDU001033500 |
| AMEX60DD008950 | DV515_00017160[nr]\|G0S2[hs] |
| AMEX60DDU001035307 | CNTNAP1.L[nr]\|CNTNAP1[hs] |
| AMEX60DD023210 | U2SURP |
| AMEX60DD030251 | LOC107982772[nr]\|PCDHGA3[hs] |
| AMEX60DD054456 | AMEX60DD054456 |
| AMEX60DDU001038801 | ERV3-2[hs] |
| AMEX60DDU001011269 | AMEX60DDU001011269 |
| AMEX60DD026221 | AMEX60DD026221 |
| AMEX60DD020845 | AMEX60DD020845 |
| AMEX60DD049186 | AMEX60DD049186 |
| AMEX60DDU001037203 | AMEX60DDU001037203 |
| AMEX60DDU001038900 | LOC106731944[nr] |
| AMEX60DDU001038651 | AMEX60DDU001038651 |
| AMEX60DD055782 | PSMD14[nr] |
| AMEX60DDU001001008 | AMEX60DDU001001008 |
| AMEX60DDU001006270 | AMEX60DDU001006270 |
| AMEX60DDU001002895 | AMEX60DDU001002895 |
| AMEX60DDU001024343 | AMEX60DDU001024343 |
| AMEX60DDU001010170 | AMEX60DDU001010170 |
| AMEX60DDU001003270 | AMEX60DDU001003270 |
| AMEX60DDU001039312 | AMEX60DDU001039312 |
| AMEX60DD003827 | AMEX60DD003827 |
| AMEX60DD035338 | CNST |
| AMEX60DDU001029871 | AMEX60DDU001029871 |
| AMEX60DDU001019258 | AMEX60DDU001019258 |
| AMEX60DDU001035872 | LOC102461666[nr] |
| AMEX60DDU001031761 | AMEX60DDU001031761 |
| AMEX60DDU001009923 | PARPI_0031212[nr] |
| AMEX60DDU001035472 | AMEX60DDU001035472 |
| AMEX60DD047905 | AMEX60DD047905 |
| AMEX60DDU001013334 | AMEX60DDU001013334 |
| AMEX60DD001609 | KCNMB2 |
| AMEX60DD009015 | AMEX60DD009015 |
| AMEX60DDU001019384 | AMEX60DDU001019384 |
| AMEX60DDU001008736 | AMEX60DDU001008736 |
| AMEX60DDU001029833 | AMEX60DDU001029833 |
| AMEX60DD023766 | SLMAP |
| AMEX60DDU001038584 | AMEX60DDU001038584 |
| AMEX60DD015098 | AMEX60DD015098 |
| AMEX60DDU001011102 | LOC108718530[nr] |
| AMEX60DD040914 | LOC107106349[nr]\|ZNF268[hs] |
| AMEX60DD043637 | AMEX60DD043637 |
| AMEX60DD053006 | ATP5MD |

| | |
|---|---|
| AMEX60DD009877 | FZD2 |
| AMEX60DD047202 | AMEX60DD047202 |
| AMEX60DDU001032225 | AMEX60DDU001032225 |
| AMEX60DD005217 | OSGEP |
| AMEX60DDU001022253 | LOC112545447[nr] |
| AMEX60DD033144 | AMEX60DD033144 |
| AMEX60DD002127 | LOC102866574[nr]\|ATP6V1H[hs] |
| AMEX60DDU001027509 | AMEX60DDU001027509 |
| AMEX60DD000544 | DR999_PMT12749[nr]\|TMEM233[hs] |
| AMEX60DD030673 | NTN1 |
| AMEX60DDU001030250 | AMEX60DDU001030250 |
| AMEX60DD010538 | PRRT1 |
| AMEX60DDU001017250 | AMEX60DDU001017250 |
| AMEX60DDU001003573 | AMEX60DDU001003573 |
| AMEX60DDU001041635 | AMEX60DDU001041635 |
| AMEX60DDU001028905 | AMEX60DDU001028905 |
| AMEX60DDU001005150 | LOC112544649[nr] |
| AMEX60DDU001038289 | ROHU_007132[nr] |
| AMEX60DDU001036199 | AMEX60DDU001036199 |
| AMEX60DDU001017292 | AMEX60DDU001017292 |
| AMEX60DDU001027336 | AMEX60DDU001027336 |
| AMEX60DDU001002639 | AMEX60DDU001002639 |
| AMEX60DDU001014130 | LOC112547415[nr] |
| AMEX60DDU001011590 | AMEX60DDU001011590 |
| AMEX60DDU001040835 | AMEX60DDU001040835 |
| AMEX60DDU001017381 | AMEX60DDU001017381 |
| AMEX60DDU001022554 | AMEX60DDU001022554 |
| AMEX60DDU001004381 | AMEX60DDU001004381 |
| AMEX60DD021291 | AMEX60DD021291 |
| AMEX60DDU001023335 | AMEX60DDU001023335 |
| AMEX60DDU001002375 | AMEX60DDU001002375 |
| AMEX60DD038058 | CFAP70.L[nr]\|CFAP70[hs] |
| AMEX60DDU001032566 | LOC112945942[nr]\|MIF[hs] |
| AMEX60DDU001012365 | LOC106732724[nr] |
| AMEX60DDU001039223 | AMEX60DDU001039223 |
| AMEX60DDU001015458 | AMEX60DDU001015458 |
| AMEX60DD043485 | LOC107716806[nr] |
| AMEX60DD021261 | AMEX60DD021261 |
| AMEX60DDU001003852 | SON |
| AMEX60DD039003 | LOC114595149[nr] |
| AMEX60DDU001011036 | AMEX60DDU001011036 |
| AMEX60DDU001004230 | AMEX60DDU001004230 |
| AMEX60DDU001025655 | AMEX60DDU001025655 |
| AMEX60DDU001041356 | AMEX60DDU001041356 |
| AMEX60DD003513 | LRRC28 |

| | |
|---|---|
| AMEX60DD005840 | MTF1 |
| AMEX60DDU001009366 | AMEX60DDU001009366 |
| AMEX60DDU001028101 | AMEX60DDU001028101 |
| AMEX60DD003616 | SQOR.L[nr]\|SQOR[hs] |
| AMEX60DD049503 | MMP7 |
| AMEX60DDU001012193 | AMEX60DDU001012193 |
| AMEX60DDU001014527 | LOC108717559[nr] |
| AMEX60DD032276 | LOC108802774[nr] |
| AMEX60DD043629 | LOC115647267[nr]\|ZNF182[hs] |
| AMEX60DD015243 | LOC104942223[nr] |
| AMEX60DD037016 | AMEX60DD037016 |
| AMEX60DD043555 | HNRNPD |
| AMEX60DDU001036694 | AMEX60DDU001036694 |
| AMEX60DDU001024242 | AMEX60DDU001024242 |
| AMEX60DD002929 | AMEX60DD002929 |
| AMEX60DD049697 | DR999_PMT02274[nr]\|NARS2[hs] |
| AMEX60DD038574 | GMNN |
| AMEX60DDU001034064 | AMEX60DDU001034064 |
| AMEX60DDU001039641 | LOC112248321[nr]\|RFC4[hs] |
| AMEX60DDU001029845 | AMEX60DDU001029845 |
| AMEX60DD000129 | LOC101937578[nr]\|HIRA[hs] |
| AMEX60DD004549 | ROHU_000710[nr] |
| AMEX60DD047277 | ROHU_000710[nr] |
| AMEX60DD019710 | STIL |
| AMEX60DD015412 | RSPRY1 |
| AMEX60DDU001014754 | LOC101341195[nr] |
| AMEX60DD040972 | PRDM9[nr]\|ZNF268[hs] |
| AMEX60DD051465 | PLEKHG5 |
| AMEX60DDU001033146 | AMEX60DDU001033146 |
| AMEX60DD023134 | LOC104563648[nr]\|GLT8D1[hs] |
| AMEX60DDU001014649 | LOC115088534[nr]\|HARBI1[hs] |
| AMEX60DDU001038118 | AMEX60DDU001038118 |
| AMEX60DD051473 | AMEX60DD051473 |
| AMEX60DDU001012171 | LOC101516079[nr]\|ZNF23[hs] |
| AMEX60DDU001038265 | AMEX60DDU001038265 |
| AMEX60DD055739 | LOC104638482[nr]\|SCN2A[hs] |
| AMEX60DDU001037514 | AMEX60DDU001037514 |
| AMEX60DDU001022892 | AMEX60DDU001022892 |
| AMEX60DDU001003250 | AMEX60DDU001003250 |
| AMEX60DD048798 | OBI1 |
| AMEX60DDU001025716 | AB205_0127660[nr]\|WDR19[hs] |
| AMEX60DDU001024701 | AMEX60DDU001024701 |
| AMEX60DDU001037756 | AMEX60DDU001037756 |
| AMEX60DDU001008556 | AMEX60DDU001008556 |
| AMEX60DD048293 | PIGA |

| | |
| --- | --- |
| AMEX60DD024373 | LOC115100821[nr] |
| AMEX60DD007534 | AMEX60DD007534 |
| AMEX60DD029841 | AMEX60DD029841 |
| AMEX60DDU001023228 | AMEX60DDU001023228 |
| AMEX60DD029736 | AMEX60DD029736 |
| AMEX60DD014916 | AMEX60DD014916 |
| AMEX60DDU001019372 | AMEX60DDU001019372 |
| AMEX60DDU001034093 | AMEX60DDU001034093 |
| AMEX60DDU001023404 | AMEX60DDU001023404 |
| AMEX60DD049420 | ATM |
| AMEX60DD015211 | AMEX60DD015211 |
| AMEX60DDU001027459 | AMEX60DDU001027459 |
| AMEX60DD050915 | MAMDC4[hs] |
| AMEX60DD048807 | SLAIN1 |
| AMEX60DD048349 | AMEX60DD048349 |
| AMEX60DDU001032573 | LOC340211[hs] |
| AMEX60DDU001002739 | AMEX60DDU001002739 |
| AMEX60DDU001002543 | LOC112543511[nr] |
| AMEX60DDU001033254 | AMEX60DDU001033254 |
| AMEX60DDU001032376 | AMEX60DDU001032376 |
| AMEX60DDU001009435 | AMEX60DDU001009435 |
| AMEX60DDU001025418 | AMEX60DDU001025418 |
| AMEX60DDU001026141 | AMEX60DDU001026141 |
| AMEX60DD003476 | AMEX60DD003476 |
| AMEX60DD007569 | ALG12 |
| AMEX60DD020278 | CUNH7ORF26[nr]\|C7ORF26[hs] |
| AMEX60DDU001031829 | AMEX60DDU001031829 |
| AMEX60DD007015 | AMEX60DD007015 |
| AMEX60DDU001000500 | AMEX60DDU001000500 |
| AMEX60DDU001010120 | AMEX60DDU001010120 |
| AMEX60DD044102 | AMEX60DD044102 |
| AMEX60DD039819 | MTFR1 |
| AMEX60DDU001029159 | AMEX60DDU001029159 |
| AMEX60DD024026 | LOC112547415[nr] |
| AMEX60DD051351 | LOC107323479[nr]\|HES5[hs] |
| AMEX60DDU001035500 | AMEX60DDU001035500 |
| AMEX60DDU001025220 | AMEX60DDU001025220 |
| AMEX60DD046458 | LOC115087705[nr] |
| AMEX60DDU001023598 | DPX16_2238[nr] |
| AMEX60DDU001036661 | AMEX60DDU001036661 |
| AMEX60DDU001014170 | LOC102351234[nr] |
| AMEX60DD023195 | PDZRN3 |
| AMEX60DDU001041133 | AMEX60DDU001041133 |
| AMEX60DD033663 | AMEX60DD033663 |
| AMEX60DDU001026475 | AMEX60DDU001026475 |

| | |
| --- | --- |
| AMEX60DD052095 | N/A |
| AMEX60DD016391 | SLC17A7.S[nr]\|SLC17A6[hs] |
| AMEX60DDU001038241 | AMEX60DDU001038241 |
| AMEX60DD039894 | MSC |
| AMEX60DDU001039392 | LOC111606787[nr]\|ENV[hs] |
| AMEX60DDU001039239 | LOC115084588[nr] |
| AMEX60DD004172 | AMEX60DD004172 |
| AMEX60DDU001015712 | AMEX60DDU001015712 |
| AMEX60DD035002 | LOC115467331[nr]\|CDC40[hs] |
| AMEX60DDU001015293 | AMEX60DDU001015293 |
| AMEX60DD051444 | CHD5 |
| AMEX60DDU001025715 | AMEX60DDU001025715 |
| AMEX60DD002391 | AMEX60DD002391 |
| AMEX60DD004274 | AMEX60DD004274 |
| AMEX60DD019080 | KYAT3 |
| AMEX60DDU001005936 | AMEX60DDU001005936 |
| AMEX60DDU001033847 | AMEX60DDU001033847 |
| AMEX60DDU001006080 | AMEX60DDU001006080 |
| AMEX60DDU001024419 | EIF2B2[nr] |
| AMEX60DDU001022261 | AMEX60DDU001022261 |
| AMEX60DD012561 | AMEX60DD012561 |
| AMEX60DDU001040593 | AMEX60DDU001040593 |
| AMEX60DDU001039922 | AMEX60DDU001039922 |
| AMEX60DDU001021086 | XELAEV_18000510MG[nr] |
| AMEX60DDU001029839 | AMEX60DDU001029839 |
| AMEX60DDU001018935 | VMD2[nr] |
| AMEX60DDU001024189 | AMEX60DDU001024189 |
| AMEX60DD028346 | LOC111946461[nr] |
| AMEX60DDU001022130 | LOC114865611[nr]\|ERV3-2[hs] |
| AMEX60DDU001027175 | UY3_00081[nr] |
| AMEX60DD017225 | PARPI_0006473[nr]\|ZDHHC7[hs] |
| AMEX60DDU001030576 | LOC106531281[nr] |
| AMEX60DDU001000958 | AMEX60DDU001000958 |
| AMEX60DDU001012833 | AMEX60DDU001012833 |
| AMEX60DD014747 | PARPI_0009866[nr] |
| AMEX60DDU001028998 | AMEX60DDU001028998 |
| AMEX60DDU001020473 | AMEX60DDU001020473 |
| AMEX60DDU001003771 | AMEX60DDU001003771 |
| AMEX60DDU001009534 | IP6K3[nr] |
| AMEX60DDU001021752 | AMEX60DDU001021752 |
| AMEX60DDU001040936 | AMEX60DDU001040936 |
| AMEX60DD017128 | RNF166 |
| AMEX60DDU001036710 | LOC109054355[nr] |
| AMEX60DDU001028930 | AMEX60DDU001028930 |
| AMEX60DDU001007226 | LOC112432775[nr] |

| | |
|---|---|
| AMEX60DDU001025254 | AMEX60DDU001025254 |
| AMEX60DDU001031336 | AMEX60DDU001031336 |
| AMEX60DDU001009519 | LOC115084588[nr] |
| AMEX60DD042138 | DHX36.S[nr] |
| AMEX60DDU001009694 | TMEM131 |
| AMEX60DD029537 | LOC101943530[nr] |
| AMEX60DDU001032008 | LOC108704594[nr] |
| AMEX60DDU001008861 | LOC106702273[nr]\|ENV[hs] |
| AMEX60DDU001027902 | AMEX60DDU001027902 |
| AMEX60DD008752 | AMEX60DD008752 |
| AMEX60DD015794 | AMEX60DD015794 |
| AMEX60DDU001040039 | AMEX60DDU001040039 |
| AMEX60DD043885 | MAPK10.L[nr]\|MAPK10[hs] |
| AMEX60DDU001030887 | AMEX60DDU001030887 |
| AMEX60DD004227 | INTS14 |
| AMEX60DDU001033189 | AMEX60DDU001033189 |
| AMEX60DD009813 | DR999_PMT06141[nr]\|RPL27[hs] |
| AMEX60DDU001031679 | AMEX60DDU001031679 |
| AMEX60DD051074 | POLE3 |
| AMEX60DDU001009805 | AMEX60DDU001009805 |
| AMEX60DD022561 | LOC115094424[nr] |
| AMEX60DD009168 | AMEX60DD009168 |
| AMEX60DDU001006320 | AMEX60DDU001006320 |
| AMEX60DDU001005304 | AMEX60DDU001005304 |
| AMEX60DD004679 | AMEX60DD004679 |
| AMEX60DD051844 | AB205_0129260[nr]\|ZSWIM8[hs] |
| AMEX60DDU001035806 | AMEX60DDU001035806 |
| AMEX60DD050442 | AMEX60DD050442 |
| AMEX60DDU001025659 | LOC102461666[nr] |
| AMEX60DD042707 | MONAX_5E023596[nr]\|FBXL17[hs] |
| AMEX60DDU001005487 | AMEX60DDU001005487 |
| AMEX60DD041644 | PIK3C3 |
| AMEX60DDU001028430 | LOC115204871[nr] |
| AMEX60DDU001008939 | AMEX60DDU001008939 |
| AMEX60DD022317 | TSC22D3 |
| AMEX60DD054179 | GTF2IRD1 |
| AMEX60DD031399 | CBX2 |
| AMEX60DD042561 | POLR3G |
| AMEX60DD050671 | DNLZ |
| AMEX60DD049427 | ACAT1 |
| AMEX60DDU001013390 | LOC115458644[nr]\|TRIM56[hs] |
| AMEX60DDU001032842 | AMEX60DDU001032842 |
| AMEX60DDU001035681 | AMEX60DDU001035681 |
| AMEX60DD043540 | LOC102345931[nr] |
| AMEX60DDU001018962 | AMEX60DDU001018962 |

| | |
| --- | --- |
| AMEX60DDU001013547 | FAAP100 |
| AMEX60DDU001033913 | AMEX60DDU001033913 |
| AMEX60DDU001028169 | AMEX60DDU001028169 |
| AMEX60DDU001016674 | AMEX60DDU001016674 |
| AMEX60DDU001013219 | AMEX60DDU001013219 |
| AMEX60DDU001011646 | HGFAC[nr] |
| AMEX60DD004587 | RAB3IL1 |
| AMEX60DDU001037906 | PEG10[nr]\|HCG_1642748[hs] |
| AMEX60DDU001016238 | LOC115426258[nr]\|HARBI1[hs] |
| AMEX60DD044795 | UGT8 |
| AMEX60DD045051 | GATB |
| AMEX60DDU001041123 | AMEX60DDU001041123 |
| AMEX60DD034694 | PTPRK |
| AMEX60DD035932 | EPAS1 |
| AMEX60DDU001016204 | AMEX60DDU001016204 |
| AMEX60DDU001036936 | AMEX60DDU001036936 |
| AMEX60DD001465 | AMEX60DD001465 |
| AMEX60DD043634 | LOC115094265[nr]\|ZNF250[hs] |
| AMEX60DDU001029238 | D9C73_028124[nr] |
| AMEX60DD015803 | LOC115094349[nr]\|ZNF776[hs] |
| AMEX60DD009231 | GSTM1[hs] |
| AMEX60DDU001011681 | LOC102461666[nr] |
| AMEX60DD016107 | LOC115076136[nr]\|CD22[hs] |
| AMEX60DDU001036921 | AMEX60DDU001036921 |
| AMEX60DD026178 | LOC103211637[nr]\|ZNF23[hs] |
| AMEX60DDU001036757 | AMEX60DDU001036757 |
| AMEX60DDU001028163 | AMEX60DDU001028163 |
| AMEX60DD049428 | XELAEV_18033295MG[nr] |
| AMEX60DDU001039785 | AMEX60DDU001039785 |
| AMEX60DD053936 | AMEX60DD053936 |
| AMEX60DD035358 | EFCAB2 |
| AMEX60DDU001028783 | AMEX60DDU001028783 |
| AMEX60DD021260 | TMEM159 |
| AMEX60DD017555 | LOC107982642[nr] |
| AMEX60DDU001011787 | AMEX60DDU001011787 |
| AMEX60DDU001036213 | AMEX60DDU001036213 |
| AMEX60DDU001030387 | AMEX60DDU001030387 |
| AMEX60DD025622 | HCFC1 |
| AMEX60DDU001030518 | AMEX60DDU001030518 |
| AMEX60DD000256 | PARPI_0011647[nr]\|CLTCL1[hs] |
| AMEX60DDU001026736 | AMEX60DDU001026736 |
| AMEX60DD002547 | VDAC2 |
| AMEX60DD009720 | RNF113A |
| AMEX60DDU001024126 | AMEX60DDU001024126 |
| AMEX60DD031893 | AMEX60DD031893 |

| | |
|---|---|
| AMEX60DD051648 | LOC114468322[nr] |
| AMEX60DDU001015557 | AMEX60DDU001015557 |
| AMEX60DD054811 | AMEX60DD054811 |
| AMEX60DDU001004633 | AMEX60DDU001004633 |
| AMEX60DDU001001440 | AMEX60DDU001001440 |
| AMEX60DD052092 | CDC42[nr] |
| AMEX60DD042343 | AMEX60DD042343 |
| AMEX60DDU001017429 | AMEX60DDU001017429 |
| AMEX60DD017418 | LOC115823720[nr] |
| AMEX60DDU001033495 | D9C73_027967[nr] |
| AMEX60DDU001014324 | AMEX60DDU001014324 |
| AMEX60DDU001030594 | AMEX60DDU001030594 |
| AMEX60DD039955 | D4764_17G0006980[nr] |
| AMEX60DDU001003510 | CLPTM1L |
| AMEX60DD032613 | DPYSL5[nr] |
| AMEX60DD046697 | NPM1[nr] |
| AMEX60DDU001003622 | AMEX60DDU001003622 |
| AMEX60DD019887 | PTCH2 |
| AMEX60DD000170 | ZDHHC8 |
| AMEX60DDU001000847 | AMEX60DDU001000847 |
| AMEX60DDU001015154 | AMEX60DDU001015154 |
| AMEX60DD012900 | AMEX60DD012900 |
| AMEX60DD004419 | PIDD1 |
| AMEX60DD030420 | DR999_PMT01757[nr]\|RANBP17[hs] |
| AMEX60DDU001003581 | N/A |
| AMEX60DDU001022904 | AMEX60DDU001022904 |
| AMEX60DDU001006338 | LOC113745982[nr] |
| AMEX60DD054702 | RPH3AL |
| AMEX60DDU001041052 | AMEX60DDU001041052 |
| AMEX60DD014586 | LSM7 |
| AMEX60DDU001038639 | AMEX60DDU001038639 |
| AMEX60DD038737 | AMEX60DD038737 |
| AMEX60DD035495 | AMEX60DD035495 |
| AMEX60DDU001036020 | AMEX60DDU001036020 |
| AMEX60DD038319 | TFAP2A |
| AMEX60DDU001009834 | LOC107983321[nr] |
| AMEX60DDU001012205 | AMEX60DDU001012205 |
| AMEX60DD026848 | COPS7A |
| AMEX60DD035640 | MDH1 |
| AMEX60DD022987 | LOC114595135[nr]\|ZNF850[hs] |
| AMEX60DDU001016792 | GSONMT00059580001[nr] |
| AMEX60DDU001017967 | AMEX60DDU001017967 |
| AMEX60DD027928 | LOC102461666[nr] |
| AMEX60DD044939 | LOC102461666[nr] |
| AMEX60DDU001029009 | LOC115460728[nr] |

| | |
|---|---|
| AMEX60DDU001018476 | LOC115083494[nr] |
| AMEX60DDU001036229 | LOC107982642[nr] |
| AMEX60DD009625 | PRDM9[nr]\|ZNF180[hs] |
| AMEX60DDU001034535 | AMEX60DDU001034535 |
| AMEX60DD055975 | LOC115472519[nr] |
| AMEX60DDU001041495 | AMEX60DDU001041495 |
| AMEX60DDU001037142 | AMEX60DDU001037142 |
| AMEX60DDU001019410 | VMD2[nr] |
| AMEX60DDU001022661 | AMEX60DDU001022661 |
| AMEX60DDU001004714 | LOC103775163[nr]\|PRPF40A[hs] |
| AMEX60DDU001014112 | AMEX60DDU001014112 |
| AMEX60DD016562 | AMEX60DD016562 |
| AMEX60DD056179 | GYPC |
| AMEX60DD034351 | AMEX60DD034351 |
| AMEX60DD053888 | ATP5MG |
| AMEX60DDU001028358 | AMEX60DDU001028358 |
| AMEX60DDU001021220 | LOC112543511[nr] |
| AMEX60DDU001024903 | SPON2 |
| AMEX60DD036566 | MEA1[nr] |
| AMEX60DDU001000435 | AMEX60DDU001000435 |
| AMEX60DD054675 | AMEX60DD054675 |
| AMEX60DDU001020582 | AMEX60DDU001020582 |
| AMEX60DD056558 | AMEX60DD056558 |
| AMEX60DD012600 | AMEX60DD012600 |
| AMEX60DDU001022845 | AMEX60DDU001022845 |
| AMEX60DDU001039718 | AMEX60DDU001039718 |
| AMEX60DDU001001495 | AMEX60DDU001001495 |
| AMEX60DD054872 | LOC102348088[nr] |
| AMEX60DD046434 | GM13212[nr] |
| AMEX60DD032090 | AMEX60DD032090 |
| AMEX60DD034730 | HEY2 |
| AMEX60DDU001028272 | LOC106096529[nr] |
| AMEX60DDU001022632 | IP6K3[nr] |
| AMEX60DDU001021924 | DPX16_22896[nr] |
| AMEX60DD053157 | AMEX60DD053157 |
| AMEX60DD050527 | RABEPK |
| AMEX60DDU001005375 | AMEX60DDU001005375 |
| AMEX60DDU001028971 | AMEX60DDU001028971 |
| AMEX60DD023026 | LOC100357965[nr] |
| AMEX60DD034605 | LYST |
| AMEX60DDU001029375 | AMEX60DDU001029375 |
| AMEX60DD006134 | LOC108803380[nr] |
| AMEX60DD024503 | TREES_T100006453[nr] |
| AMEX60DDU001013835 | LOC107982642[nr] |
| AMEX60DDU001038815 | AMEX60DDU001038815 |

| | |
|---|---|
| AMEX60DDU001026541 | AMEX60DDU001026541 |
| AMEX60DD039768 | SDCBP |
| AMEX60DD041151 | LOC114595135[nr]\|ZNF84[hs] |
| AMEX60DD009865 | HIGD1B |
| AMEX60DDU001015184 | AMEX60DDU001015184 |
| AMEX60DDU001023498 | LOC568735[nr] |
| AMEX60DD014036 | CPAMD8 |
| AMEX60DD052930 | SFXN3[nr]\|SFXN1[hs] |
| AMEX60DD007963 | N/A |
| AMEX60DD051633 | NDUFB8 |
| AMEX60DD045660 | LIAS |
| AMEX60DD048561 | HDD1A[nr]\|PUDP[hs] |
| AMEX60DDU001033352 | AMEX60DDU001033352 |
| AMEX60DD028139 | AMEX60DD028139 |
| AMEX60DDU001006674 | AMEX60DDU001006674 |
| AMEX60DD049078 | GPALPP1[nr] |
| AMEX60DDU001013791 | AMEX60DDU001013791 |
| AMEX60DD022750 | AMEX60DD022750 |
| AMEX60DDU001038325 | LOC106733090[nr] |
| AMEX60DD047134 | PRDM15 |
| AMEX60DD012426 | LOC114789697[nr]\|ZNF420[hs] |
| AMEX60DDU001021076 | AMEX60DDU001021076 |
| AMEX60DDU001022495 | AMEX60DDU001022495 |
| AMEX60DDU001013630 | AMEX60DDU001013630 |
| AMEX60DD015463 | DOK4 |
| AMEX60DDU001037193 | A6R68_07673[nr]\|RAB11FIP2[hs] |
| AMEX60DD009163 | LOC116219103[nr]\|TOMM6[hs] |
| AMEX60DDU001031516 | AMEX60DDU001031516 |
| AMEX60DDU001024476 | AMEX60DDU001024476 |
| AMEX60DDU001025339 | FBXO22 |
| AMEX60DDU001023087 | AMEX60DDU001023087 |
| AMEX60DDU001023558 | AMEX60DDU001023558 |
| AMEX60DDU001027707 | AMEX60DDU001027707 |
| AMEX60DD012186 | PRKD1 |
| AMEX60DDU001040462 | AMEX60DDU001040462 |
| AMEX60DD056734 | AMEX60DD056734 |
| AMEX60DDU001021897 | AMEX60DDU001021897 |
| AMEX60DDU001025794 | AMEX60DDU001025794 |
| AMEX60DDU001004706 | AMEX60DDU001004706 |
| AMEX60DDU001033350 | AMEX60DDU001033350 |
| AMEX60DD029497 | HOXC5[nr]\|HOXC6[hs] |
| AMEX60DD044362 | LOC109108976[nr] |
| AMEX60DDU001033940 | AMEX60DDU001033940 |
| AMEX60DD031968 | FARSA |
| AMEX60DDU001010291 | AMEX60DDU001010291 |

| | |
| --- | --- |
| AMEX60DD049472 | Y1Q_0019588[nr] |
| AMEX60DDU001009794 | AMEX60DDU001009794 |
| AMEX60DD038562 | AMEX60DD038562 |
| AMEX60DDU001031300 | AMEX60DDU001031300 |
| AMEX60DD020856 | LOC104462203[nr]\|RAB26[hs] |
| AMEX60DDU001030525 | AMEX60DDU001030525 |
| AMEX60DDU001025314 | AMEX60DDU001025314 |
| AMEX60DD022154 | AMEX60DD022154 |
| AMEX60DDU001015342 | LOC115372353[nr] |
| AMEX60DDU001032086 | AMEX60DDU001032086 |
| AMEX60DD019397 | AMEX60DD019397 |
| AMEX60DD009550 | AMEX60DD009550 |
| AMEX60DD032609 | AMEX60DD032609 |
| AMEX60DDU001020084 | LOC102461666[nr] |
| AMEX60DD012550 | AMEX60DD012550 |
| AMEX60DD015232 | AMEX60DD015232 |
| AMEX60DD015695 | AMEX60DD015695 |
| AMEX60DD015871 | AMEX60DD015871 |
| AMEX60DD017642 | AMEX60DD017642 |
| AMEX60DD021513 | LUC7L |
| AMEX60DD039413 | PSMG2 |
| AMEX60DDU001032503 | AMEX60DDU001032503 |
| AMEX60DDU001042268 | AMEX60DDU001042268 |
| AMEX60DD008219 | LEMD3 |
| AMEX60DDU001002624 | AMEX60DDU001002624 |
| AMEX60DDU001025432 | AMEX60DDU001025432 |
| AMEX60DD007134 | AMEX60DD007134 |
| AMEX60DDU001040097 | AMEX60DDU001040097 |
| AMEX60DD010889 | AMEX60DD010889 |
| AMEX60DD006755 | AMEX60DD006755 |
| AMEX60DD014037 | LOC112841841[nr] |
| AMEX60DDU001016577 | AMEX60DDU001016577 |
| AMEX60DDU001020562 | PARPI_0007353[nr] |
| AMEX60DDU001040563 | LOC115604390[nr] |
| AMEX60DD028493 | AMEX60DD028493 |
| AMEX60DDU001017215 | LOC108802642[nr]\|HARBI1[hs] |
| AMEX60DDU001009400 | AMEX60DDU001009400 |
| AMEX60DD018236 | COP1 |
| AMEX60DDU001039983 | AMEX60DDU001039983 |
| AMEX60DD056809 | LOC115458147[nr]\|ZNF470[hs] |
| AMEX60DDU001039212 | AMEX60DDU001039212 |
| AMEX60DDU001037165 | AMEX60DDU001037165 |
| AMEX60DD047036 | RCSD1 |
| AMEX60DD054745 | TRPV1 |
| AMEX60DDU001002353 | AMEX60DDU001002353 |

| | |
|---|---|
| AMEX60DD025882 | ROHU_034106[nr]\|ZBED8[hs] |
| AMEX60DDU001022031 | AMEX60DDU001022031 |
| AMEX60DDU001007676 | LOC496091[nr]\|RTL1[hs] |
| AMEX60DDU001037272 | AMEX60DDU001037272 |
| AMEX60DD026666 | AMEX60DD026666 |
| AMEX60DDU001036945 | M1AP[nr] |
| AMEX60DDU001000121 | LOC115547920[nr] |
| AMEX60DD049551 | AMOTL1 |
| AMEX60DD038007 | AMEX60DD038007 |
| AMEX60DD000400 | DDT |
| AMEX60DDU001034025 | LOC102461666[nr] |
| AMEX60DD000449 | AMEX60DD000449 |
| AMEX60DDU001012853 | AMEX60DDU001012853 |
| AMEX60DD030184 | DELE1 |
| AMEX60DDU001003625 | AMEX60DDU001003625 |
| AMEX60DDU001001761 | CFAP161[nr] |
| AMEX60DDU001005928 | AMEX60DDU001005928 |
| AMEX60DD026079 | ZNF84[nr]\|ZNF658[hs] |
| AMEX60DDU001027654 | AMEX60DDU001027654 |
| AMEX60DDU001034398 | AMEX60DDU001034398 |
| AMEX60DD034504 | TBP |
| AMEX60DDU001026082 | LOC112543511[nr] |
| AMEX60DD047313 | MIS18A |
| AMEX60DD052045 | LOC111769184[nr] |
| AMEX60DDU001023965 | AMEX60DDU001023965 |
| AMEX60DDU001005733 | LOC112547415[nr] |
| AMEX60DDU001024372 | AMEX60DDU001024372 |
| AMEX60DDU001022539 | FMO5.2[nr]\|FMO5[hs] |
| AMEX60DD019817 | LOC107317608[nr]\|PIK3R3[hs] |
| AMEX60DD049834 | PGM2L1 |
| AMEX60DD004513 | LOC115469001[nr] |
| AMEX60DDU001020502 | ROHU_035623[nr] |
| AMEX60DDU001018228 | AMEX60DDU001018228 |
| AMEX60DD018800 | AMEX60DD018800 |
| AMEX60DDU001000660 | LOC100158321[nr] |
| AMEX60DDU001007233 | LOC104077986[nr]\|ROCK1[hs] |
| AMEX60DD019730 | LOC115471796[nr]\|CYP4B1[hs] |
| AMEX60DDU001013419 | LOC108702355[nr]\|TRIM69[hs] |
| AMEX60DD026077 | AMEX60DD026077 |
| AMEX60DDU001006795 | AMEX60DDU001006795 |
| AMEX60DD016189 | AMEX60DD016189 |
| AMEX60DD017517 | AMEX60DD017517 |
| AMEX60DD001021 | LOC113837993[nr] |
| AMEX60DDU001005260 | L1TD1-LIKE[nr] |
| AMEX60DD002256 | AMEX60DD002256 |

| | |
| --- | --- |
| AMEX60DDU001010420 | AMEX60DDU001010420 |
| AMEX60DDU001031757 | PARPI_0027204[nr] |
| AMEX60DD008470 | AMEX60DD008470 |
| AMEX60DDU001003009 | AMEX60DDU001003009 |
| AMEX60DD047192 | LOC104464961[nr]\|DYRK1A[hs] |
| AMEX60DDU001023845 | AMEX60DDU001023845 |
| AMEX60DDU001002130 | AMEX60DDU001002130 |
| AMEX60DD044123 | PCGF3 |
| AMEX60DD028695 | DR999_PMT15512[nr]\|TTI1[hs] |
| AMEX60DD041927 | WDR70 |
| AMEX60DD013819 | LOC115097705[nr]\|SPIN1[hs] |
| AMEX60DD010556 | LOC115085847[nr]\|TRIM52[hs] |
| AMEX60DDU001004529 | AMEX60DDU001004529 |
| AMEX60DD056728 | ZNF583[nr]\|ZNF570[hs] |
| AMEX60DDU001041470 | LOC115572840[nr] |
| AMEX60DDU001004999 | AMEX60DDU001004999 |
| AMEX60DD023076 | LOC114199491[nr]\|PRDM9[hs] |
| AMEX60DDU001001563 | UY3_09865[nr] |
| AMEX60DDU001021800 | AMEX60DDU001021800 |
| AMEX60DDU001016228 | AMEX60DDU001016228 |
| AMEX60DD011898 | DR999_PMT01272[nr]\|SYNJ2BP[hs] |
| AMEX60DD020618 | VPS35L |
| AMEX60DD045056 | ERCC8[nr] |
| AMEX60DDU001025995 | AMEX60DDU001025995 |
| AMEX60DD040919 | LOC114789697[nr]\|ZNF583[hs] |
| AMEX60DD027875 | GRK6 |
| AMEX60DDU001003775 | AMEX60DDU001003775 |
| AMEX60DDU001010201 | AMEX60DDU001010201 |
| AMEX60DD033313 | LOC114481864[nr] |
| AMEX60DDU001019919 | LOC101944505[nr] |
| AMEX60DDU001002332 | AMEX60DDU001002332 |
| AMEX60DDU001010270 | AMEX60DDU001010270 |
| AMEX60DDU001024942 | AMEX60DDU001024942 |
| AMEX60DDU001027017 | AMEX60DDU001027017 |
| AMEX60DD012358 | TRHD.S[nr] |
| AMEX60DDU001028718 | AMEX60DDU001028718 |
| AMEX60DDU001039142 | ASPDH[nr] |
| AMEX60DDU001002654 | AMEX60DDU001002654 |
| AMEX60DDU001042174 | AMEX60DDU001042174 |
| AMEX60DDU001026593 | AMEX60DDU001026593 |
| AMEX60DDU001015394 | AMEX60DDU001015394 |
| AMEX60DDU001009101 | LOC112117576[nr] |
| AMEX60DDU001010638 | AMEX60DDU001010638 |
| AMEX60DD051951 | CADR_000009016[nr]\|GRID1[hs] |
| AMEX60DDU001030276 | AMEX60DDU001030276 |

| | |
| --- | --- |
| AMEX60DD007724 | TMTC3 |
| AMEX60DDU001015349 | AMEX60DDU001015349 |
| AMEX60DD003318 | DNTS_030562[nr] |
| AMEX60DDU001008867 | AMEX60DDU001008867 |
| AMEX60DDU001034240 | AMEX60DDU001034240 |
| AMEX60DDU001018329 | LOC111559199[nr] |
| AMEX60DD002617 | AMEX60DD002617 |
| AMEX60DDU001002838 | PPP6R2 |
| AMEX60DDU001031467 | AMEX60DDU001031467 |
| AMEX60DD015071 | AMEX60DD015071 |
| AMEX60DDU001039798 | AMEX60DDU001039798 |
| AMEX60DDU001010329 | AMEX60DDU001010329 |
| AMEX60DDU001038333 | AMEX60DDU001038333 |
| AMEX60DDU001036741 | AMEX60DDU001036741 |
| AMEX60DDU001024250 | AMEX60DDU001024250 |
| AMEX60DDU001016036 | AMEX60DDU001016036 |
| AMEX60DD043032 | XELAEV_18006972MG[nr] |
| AMEX60DDU001007488 | AMEX60DDU001007488 |
| AMEX60DD053571 | AMEX60DD053571 |
| AMEX60DDU001039439 | AMEX60DDU001039439 |
| AMEX60DDU001022887 | AMEX60DDU001022887 |
| AMEX60DD043536 | POLR2B |
| AMEX60DDU001010651 | AMEX60DDU001010651 |
| AMEX60DD042443 | MRPS27 |
| AMEX60DDU001007588 | AMEX60DDU001007588 |
| AMEX60DD022624 | CAPN7[hs] |
| AMEX60DD037235 | NDUFA1 |
| AMEX60DDU001039460 | AMEX60DDU001039460 |
| AMEX60DDU001016958 | AMEX60DDU001016958 |
| AMEX60DD029989 | KANSL2 |
| AMEX60DD013826 | AMEX60DD013826 |
| AMEX60DD032929 | ENPP5 |
| AMEX60DDU001019804 | VMD2[nr] |
| AMEX60DDU001036798 | AMEX60DDU001036798 |
| AMEX60DDU001011172 | AMEX60DDU001011172 |
| AMEX60DD049564 | MRE11 |
| AMEX60DD012388 | LOC114789697[nr]\|ZSCAN2[hs] |
| AMEX60DD014773 | MLLT11 |
| AMEX60DDU001014976 | LOC112544205[nr] |
| AMEX60DDU001034818 | AMEX60DDU001034818 |
| AMEX60DD004626 | DDB1 |
| AMEX60DDU001021205 | AMEX60DDU001021205 |
| AMEX60DDU001013308 | AMEX60DDU001013308 |
| AMEX60DDU001015031 | AMEX60DDU001015031 |
| AMEX60DD010546 | AMEX60DD010546 |

| | |
|---|---|
| AMEX60DD052278 | LOC108792941[nr]\|ERLIN1[hs] |
| AMEX60DD009511 | SLC22A17 |
| AMEX60DDU001019134 | LOC115083291[nr]\|HARBI1[hs] |
| AMEX60DD053809 | OAF |
| AMEX60DD000815 | GIT2 |
| AMEX60DDU001029449 | AMEX60DDU001029449 |
| AMEX60DDU001013064 | AMEX60DDU001013064 |
| AMEX60DDU001034236 | AMEX60DDU001034236 |
| AMEX60DDU001041050 | LOC115396492[nr] |
| AMEX60DD039509 | ANKRD29 |
| AMEX60DD021056 | PARPI_0024608[nr]\|TIMM17B[hs] |
| AMEX60DD026732 | PHC1 |
| AMEX60DD010735 | DXO |
| AMEX60DD028077 | CAVIN2 |
| AMEX60DD032934 | AMEX60DD032934 |
| AMEX60DDU001038984 | AMEX60DDU001038984 |
| AMEX60DDU001012107 | GSONMT00027998001[nr]\|RTL1[hs] |
| AMEX60DD007017 | AMEX60DD007017 |
| AMEX60DDU001021282 | LOC115073442[nr] |
| AMEX60DD053355 | LOC113746826[nr]\|LOC105373926[hs] |
| AMEX60DD046224 | AMEX60DD046224 |
| AMEX60DDU001040688 | AMEX60DDU001040688 |
| AMEX60DD032074 | LOC115465997[nr]\|SURF4[hs] |
| AMEX60DD035518 | LOC109975224[nr] |
| AMEX60DD025422 | AHNAK |
| AMEX60DDU001021769 | AMEX60DDU001021769 |
| AMEX60DDU001025001 | LOC108264080[nr] |
| AMEX60DDU001036003 | AMEX60DDU001036003 |
| AMEX60DD000277 | AMEX60DD000277 |
| AMEX60DDU001034586 | AMEX60DDU001034586 |
| AMEX60DD028823 | AMEX60DD028823 |
| AMEX60DD043081 | AMEX60DD043081 |
| AMEX60DDU001041005 | AMEX60DDU001041005 |
| AMEX60DD034160 | SLC35F1 |
| AMEX60DD041460 | AMEX60DD041460 |
| AMEX60DDU001022166 | AMEX60DDU001022166 |
| AMEX60DD035295 | LOC104075765[nr]\|RYR2[hs] |
| AMEX60DD006298 | BMT2 |
| AMEX60DD049360 | AMEX60DD049360 |
| AMEX60DDU001025206 | LOC111611030[nr] |
| AMEX60DDU001023096 | LOC115085012[nr] |
| AMEX60DD053078 | AMEX60DD053078 |
| AMEX60DDU001003680 | AMEX60DDU001003680 |
| AMEX60DDU001029614 | AMEX60DDU001029614 |
| AMEX60DDU001002712 | AMEX60DDU001002712 |

| | |
| --- | --- |
| AMEX60DDU001040670 | LOC115470590[nr]\|HARBI1[hs] |
| AMEX60DDU001000299 | LOC115561610[nr] |
| AMEX60DD013250 | AMEX60DD013250 |
| AMEX60DDU001002295 | STX6 |
| AMEX60DDU001023834 | AMEX60DDU001023834 |
| AMEX60DDU001013493 | LOC108710362[nr] |
| AMEX60DD017228 | AMEX60DD017228 |
| AMEX60DD019071 | AMEX60DD019071 |
| AMEX60DD027383 | AMEX60DD027383 |
| AMEX60DD027412 | AMEX60DD027412 |
| AMEX60DDU001000308 | LOC106098505[nr] |
| AMEX60DDU001038910 | LOC115383123[nr] |
| AMEX60DDU001033817 | AMEX60DDU001033817 |
| AMEX60DD049011 | AMEX60DD049011 |
| AMEX60DD053212 | MGC116497[nr]\|PNLIP[hs] |
| AMEX60DD021082 | WDR13 |
| AMEX60DD023720 | CACNA2D3 |
| AMEX60DDU001026219 | AMEX60DDU001026219 |
| AMEX60DDU001005805 | LOC106705729[nr] |
| AMEX60DD043589 | LOC108706782[nr]\|SMIM18[hs] |
| AMEX60DD039034 | CTNNAL1 |
| AMEX60DDU001011014 | AMEX60DDU001011014 |
| AMEX60DD045526 | AMEX60DD045526 |
| AMEX60DDU001035934 | LOC114645960[nr] |
| AMEX60DD049529 | LOC114595149[nr] |
| AMEX60DD040303 | EIF3E |
| AMEX60DD029531 | ATF7 |
| AMEX60DDU001041789 | AMEX60DDU001041789 |
| AMEX60DDU001015764 | LOC106705729[nr] |
| AMEX60DDU001033539 | PARPI_0013587[nr] |
| AMEX60DD033629 | TMEM30A |
| AMEX60DDU001022131 | LOC108264069[nr] |
| AMEX60DDU001007046 | AMEX60DDU001007046 |
| AMEX60DD048594 | AMEX60DD048594 |
| AMEX60DDU001031650 | LOC115408980[nr] |
| AMEX60DD018151 | VWA7 |
| AMEX60DDU001035344 | AMEX60DDU001035344 |
| AMEX60DD028103 | LOC115481749[nr]\|MS4A4A[hs] |
| AMEX60DD044204 | LOC115089250[nr] |
| AMEX60DDU001032535 | AMEX60DDU001032535 |
| AMEX60DDU001017267 | LOC102461666[nr] |
| AMEX60DD037653 | BCORL1 |
| AMEX60DDU001019270 | AMEX60DDU001019270 |
| AMEX60DD009916 | HDAC5 |
| AMEX60DD026362 | PRODH.L[nr]\|LOC102724788[hs] |

| | |
|---|---|
| AMEX60DD004589 | AMEX60DD004589 |
| AMEX60DD026240 | FANCA |
| AMEX60DDU001026640 | LOC108704757[nr] |
| AMEX60DD036787 | CCDC127 |
| AMEX60DD024023 | CNBP |
| AMEX60DDU001026449 | AMEX60DDU001026449 |
| AMEX60DDU001000004 | AMEX60DDU001000004 |
| AMEX60DD019655 | DMRTA2 |
| AMEX60DD022231 | AMEX60DD022231 |
| AMEX60DDU001025742 | AMEX60DDU001025742 |
| AMEX60DDU001029029 | AMEX60DDU001029029 |
| AMEX60DDU001006158 | AMEX60DDU001006158 |
| AMEX60DDU001003980 | LOC102461666[nr] |
| AMEX60DD002597 | AMEX60DD002597 |
| AMEX60DDU001028653 | N/A |
| AMEX60DD049923 | AMEX60DD049923 |
| AMEX60DDU001036426 | LOC115370421[nr] |
| AMEX60DDU001011717 | AMEX60DDU001011717 |
| AMEX60DD017421 | AMEX60DD017421 |
| AMEX60DDU001027149 | AMEX60DDU001027149 |
| AMEX60DD023605 | AMEX60DD023605 |
| AMEX60DD022049 | SEC61G |
| AMEX60DDU001005919 | AMEX60DDU001005919 |
| AMEX60DD025307 | LOC112547415[nr] |
| AMEX60DD056448 | LOC107133724[nr]\|ZNF84[hs] |
| AMEX60DDU001002440 | AMEX60DDU001002440 |
| AMEX60DDU001023990 | AMEX60DDU001023990 |
| AMEX60DDU001019956 | AMEX60DDU001019956 |
| AMEX60DD044042 | BMPR1B[nr] |
| AMEX60DD044344 | FOCAD |
| AMEX60DD016694 | URI1 |
| AMEX60DDU001007554 | LOC115815443[nr]\|RTL1[hs] |
| AMEX60DDU001000072 | LOC102461666[nr] |
| AMEX60DD011954 | AMEX60DD011954 |
| AMEX60DD027729 | GRPEL2 |
| AMEX60DDU001022227 | AMEX60DDU001022227 |
| AMEX60DD011389 | AMEX60DD011389 |
| AMEX60DD036665 | PRDM9 |
| AMEX60DDU001041363 | AMEX60DDU001041363 |
| AMEX60DDU001023043 | RIPOR1 |
| AMEX60DDU001026965 | LOC107125165[nr] |
| AMEX60DDU001017787 | AMEX60DDU001017787 |
| AMEX60DD029021 | AMEX60DD029021 |
| AMEX60DDU001001657 | LOC115079566[nr]\|ACSBG2[hs] |
| AMEX60DDU001009611 | AMEX60DDU001009611 |

| | |
|---|---|
| AMEX60DDU001033714 | LOC115088534[nr]\|HARBI1[hs] |
| AMEX60DD012576 | LOC100491442[nr]\|HARBI1[hs] |
| AMEX60DD031644 | AMEX60DD031644 |
| AMEX60DD033689 | LOC102445988[nr] |
| AMEX60DDU001013571 | AMEX60DDU001013571 |
| AMEX60DDU001026604 | AMEX60DDU001026604 |
| AMEX60DDU001017018 | AMEX60DDU001017018 |
| AMEX60DD041777 | AMEX60DD041777 |
| AMEX60DDU001034511 | AMEX60DDU001034511 |
| AMEX60DDU001019203 | AMEX60DDU001019203 |
| AMEX60DD024494 | AMEX60DD024494 |
| AMEX60DDU001026007 | DPX16_22896[nr] |
| AMEX60DDU001036149 | AMEX60DDU001036149 |
| AMEX60DDU001033636 | LOC107105187[nr] |
| AMEX60DDU001007561 | AMEX60DDU001007561 |
| AMEX60DD033261 | LOC115531649[nr] |
| AMEX60DDU001020901 | AMEX60DDU001020901 |
| AMEX60DD010100 | AB205_0156120[nr]\|KRT19[hs] |
| AMEX60DDU001040937 | LOC108700528[nr] |
| AMEX60DDU001038140 | AMEX60DDU001038140 |
| AMEX60DDU001036307 | PRKAB1 |
| AMEX60DD029255 | CBX7 |
| AMEX60DDU001023334 | AMEX60DDU001023334 |
| AMEX60DDU001023015 | AMEX60DDU001023015 |
| AMEX60DDU001009893 | LOC112545658[nr] |
| AMEX60DD008494 | AMEX60DD008494 |
| AMEX60DD045479 | AMEX60DD045479 |
| AMEX60DDU001021358 | LOC112545658[nr] |
| AMEX60DDU001005283 | AMEX60DDU001005283 |
| AMEX60DDU001005575 | EOD39_14575[nr] |
| AMEX60DDU001014745 | LOC115472519[nr] |
| AMEX60DDU001030421 | AMEX60DDU001030421 |
| AMEX60DD010839 | LOC115466173[nr]\|HLA-DMB[hs] |
| AMEX60DDU001015867 | PRO-POL-DUTPASE[nr] |
| AMEX60DD043762 | DR999_PMT09012[nr]\|IDUA[hs] |
| AMEX60DDU001020642 | AMEX60DDU001020642 |
| AMEX60DDU001004169 | E1301_TTI003913[nr] |
| AMEX60DDU001021520 | AMEX60DDU001021520 |
| AMEX60DD028996 | AMEX60DD028996 |
| AMEX60DDU001038488 | AMEX60DDU001038488 |
| AMEX60DD023037 | PRDM7[nr]\|ZNF79[hs] |
| AMEX60DD047705 | XELAEV_18013079MG[nr] |
| AMEX60DD015026 | DENND4B |
| AMEX60DDU001035291 | AMEX60DDU001035291 |
| AMEX60DDU001008292 | AMEX60DDU001008292 |

| | |
|---|---|
| AMEX60DDU001022324 | AMEX60DDU001022324 |
| AMEX60DD014151 | AMEX60DD014151 |
| AMEX60DDU001031854 | AMEX60DDU001031854 |
| AMEX60DDU001032414 | AMEX60DDU001032414 |
| AMEX60DD002238 | LOC106490213[nr]\|FARP2[hs] |
| AMEX60DDU001004109 | IKBKB |
| AMEX60DD040970 | PRDM9[nr]\|LOC90346[hs] |
| AMEX60DDU001027125 | AMEX60DDU001027125 |
| AMEX60DD056382 | ZFAND2B.S[nr]\|ZFAND2B[hs] |
| AMEX60DDU001029212 | AMEX60DDU001029212 |
| AMEX60DDU001010138 | AMEX60DDU001010138 |
| AMEX60DD007124 | AMEX60DD007124 |
| AMEX60DD055581 | PRKRA |
| AMEX60DD031642 | BRD4[nr] |
| AMEX60DD015831 | AMEX60DD015831 |
| AMEX60DD018784 | AMEX60DD018784 |
| AMEX60DD019939 | AMEX60DD019939 |
| AMEX60DDU001029938 | AMEX60DDU001029938 |
| AMEX60DD029029 | AMEX60DD029029 |
| AMEX60DDU001007941 | AMEX60DDU001007941 |
| AMEX60DDU001040369 | AMEX60DDU001040369 |
| AMEX60DD039903 | SBSPON |
| AMEX60DDU001029018 | AMEX60DDU001029018 |
| AMEX60DDU001003961 | LOC112543511[nr] |
| AMEX60DDU001036144 | AMEX60DDU001036144 |
| AMEX60DDU001034855 | AMEX60DDU001034855 |
| AMEX60DD035223 | AMEX60DD035223 |
| AMEX60DD035510 | ARFGEF3 |
| AMEX60DDU001010689 | PARPI_0022122[nr] |
| AMEX60DD050269 | AMEX60DD050269 |
| AMEX60DDU001034288 | LOC115083494[nr] |
| AMEX60DDU001011456 | AMEX60DDU001011456 |
| AMEX60DDU001028638 | AMEX60DDU001028638 |
| AMEX60DDU001037380 | AMEX60DDU001037380 |
| AMEX60DDU001001294 | AMEX60DDU001001294 |
| AMEX60DDU001038545 | DPX16_12726[nr] |
| AMEX60DD008824 | SYCP1[nr] |
| AMEX60DDU001033549 | LOC108698892[nr]\|ERV3-2[hs] |
| AMEX60DD002565 | N/A |
| AMEX60DDU001036707 | AMEX60DDU001036707 |
| AMEX60DD014917 | RFX5 |
| AMEX60DD049733 | DPX16_12726[nr] |
| AMEX60DD048177 | PCCA |
| AMEX60DD031481 | AMEX60DD031481 |
| AMEX60DDU001028846 | AMEX60DDU001028846 |

| | |
|---|---|
| AMEX60DD056667 | LOC114803387[nr]\|ZNF554[hs] |
| AMEX60DD018904 | AMEX60DD018904 |
| AMEX60DD038876 | WDR3[nr] |
| AMEX60DD038818 | AMEX60DD038818 |
| AMEX60DD030416 | RANBP17 |
| AMEX60DDU001001963 | AMEX60DDU001001963 |
| AMEX60DD052851 | PGAM1[nr]\|PGAM2[hs] |
| AMEX60DDU001028193 | AMEX60DDU001028193 |
| AMEX60DD006772 | RASSF8 |
| AMEX60DD025639 | GDI1 |
| AMEX60DDU001011453 | LOC102461666[nr] |
| AMEX60DD056019 | CCDC93 |
| AMEX60DD011212 | LOC101344218[nr]\|OTUB2[hs] |
| AMEX60DDU001035677 | AMEX60DDU001035677 |
| AMEX60DDU001025195 | AMEX60DDU001025195 |
| AMEX60DDU001015038 | AMEX60DDU001015038 |
| AMEX60DD046220 | AMEX60DD046220 |
| AMEX60DDU001012011 | AMEX60DDU001012011 |
| AMEX60DD054597 | AMEX60DD054597 |
| AMEX60DD043214 | AB205_0070700[nr]\|RFK[hs] |
| AMEX60DDU001028476 | AMEX60DDU001028476 |
| AMEX60DD006288 | PRPF18 |
| AMEX60DDU001002899 | AMEX60DDU001002899 |
| AMEX60DDU001030220 | AMEX60DDU001030220 |
| AMEX60DDU001040133 | D9C73_028176[nr] |
| AMEX60DD020102 | LOC102346287[nr] |
| AMEX60DDU001007520 | AMEX60DDU001007520 |
| AMEX60DD046625 | LOC115425970[nr]\|THAP6[hs] |
| AMEX60DDU001008177 | AMEX60DDU001008177 |
| AMEX60DD012695 | AMEX60DD012695 |
| AMEX60DDU001042249 | AMEX60DDU001042249 |
| AMEX60DDU001015865 | LOC116219103[nr] |
| AMEX60DDU001040281 | AMEX60DDU001040281 |
| AMEX60DD034189 | LOC113119923[nr] |
| AMEX60DDU001024524 | AMEX60DDU001024524 |
| AMEX60DD012216 | CFL2 |
| AMEX60DDU001011566 | AMEX60DDU001011566 |
| AMEX60DDU001039188 | LOC115271584[nr] |
| AMEX60DD017502 | PLCG2 |
| AMEX60DDU001021746 | CCDC58 |
| AMEX60DDU001037295 | CCDC58 |
| AMEX60DD015664 | ZSCAN2[hs] |
| AMEX60DDU001014606 | AMEX60DDU001014606 |
| AMEX60DDU001032672 | AMEX60DDU001032672 |
| AMEX60DD046628 | AMEX60DD046628 |

| | |
|---|---|
| AMEX60DD030849 | WBP2 |
| AMEX60DD054949 | NAGPA |
| AMEX60DD013627 | LOC115479509[nr]\|GZMB[hs] |
| AMEX60DD008598 | LOC113408264[nr]\|KIF21B[hs] |
| AMEX60DD008235 | AMEX60DD008235 |
| AMEX60DDU001005130 | AMEX60DDU001005130 |
| AMEX60DDU001008748 | AMEX60DDU001008748 |
| AMEX60DDU001018318 | ROHU_001690[nr]\|GIN1[hs] |
| AMEX60DDU001029648 | AMEX60DDU001029648 |
| AMEX60DDU001016566 | LOC109102586[nr] |
| AMEX60DD032101 | AMEX60DD032101 |
| AMEX60DD010439 | LOC115085688[nr]\|TRIM11[hs] |
| AMEX60DDU001027091 | AMEX60DDU001027091 |
| AMEX60DD041686 | N/A |
| AMEX60DD011116 | AMEX60DD011116 |
| AMEX60DD026188 | LOC108695535[nr]\|ZNF180[hs] |
| AMEX60DD044454 | LOC115370421[nr] |
| AMEX60DDU001004553 | AMEX60DDU001004553 |
| AMEX60DD003534 | AMEX60DD003534 |
| AMEX60DD035180 | AMEX60DD035180 |
| AMEX60DD008060 | LRGUK.L[nr]\|LRGUK[hs] |
| AMEX60DD051376 | LOC115636827[nr] |
| AMEX60DD021174 | BRAT1 |
| AMEX60DD033324 | AMEX60DD033324 |
| AMEX60DD030785 | LOC110487370[nr] |
| AMEX60DD050099 | LOC115459136[nr]\|APBB1[hs] |
| AMEX60DDU001027958 | ROHU_007131[nr] |
| AMEX60DDU001013566 | LOC112547415[nr] |
| AMEX60DD054642 | AMEX60DD054642 |
| AMEX60DD006522 | PTPRB |
| AMEX60DDU001017594 | LOC115108712[nr] |
| AMEX60DDU001024300 | LOC112543511[nr] |
| AMEX60DDU001007581 | AMEX60DDU001007581 |
| AMEX60DD016172 | AMEX60DD016172 |
| AMEX60DDU001025542 | LOC106733090[nr] |
| AMEX60DDU001023482 | AMEX60DDU001023482 |
| AMEX60DDU001011709 | AMEX60DDU001011709 |
| AMEX60DDU001011197 | AMEX60DDU001011197 |
| AMEX60DDU001012161 | AMEX60DDU001012161 |
| AMEX60DDU001029604 | AMEX60DDU001029604 |
| AMEX60DD041051 | AMEX60DD041051 |
| AMEX60DD046660 | AMEX60DD046660 |
| AMEX60DD028057 | LOC102351696[nr] |
| AMEX60DDU001025443 | AMEX60DDU001025443 |
| AMEX60DDU001041668 | PARPI_0017721[nr] |

| | |
| --- | --- |
| AMEX60DDU001025022 | ABITRAM[nr] |
| AMEX60DDU001022658 | AMEX60DDU001022658 |
| AMEX60DD040214 | AMEX60DD040214 |
| AMEX60DDU001016304 | AMEX60DDU001016304 |
| AMEX60DD015879 | AMEX60DD015879 |
| AMEX60DD033288 | MBOAT2 |
| AMEX60DDU001024542 | AMEX60DDU001024542 |
| AMEX60DD001399 | GMCL1 |
| AMEX60DDU001018697 | AMEX60DDU001018697 |
| AMEX60DD055285 | AMEX60DD055285 |
| AMEX60DDU001015338 | AMEX60DDU001015338 |
| AMEX60DDU001018890 | LOC112543511[nr] |
| AMEX60DD028725 | RPL26 |
| AMEX60DD029769 | LOC115087414[nr]\|MBD5[hs] |
| AMEX60DDU001042049 | AMEX60DDU001042049 |
| AMEX60DDU001014878 | AMEX60DDU001014878 |
| AMEX60DDU001018477 | AMEX60DDU001018477 |
| AMEX60DDU001031195 | ROHU_010238[nr] |
| AMEX60DDU001015549 | AMEX60DDU001015549 |
| AMEX60DDU001024603 | AMEX60DDU001024603 |
| AMEX60DDU001030993 | LOC115371027[nr] |
| AMEX60DD013984 | SUGP2 |
| AMEX60DDU001039268 | LOC112449773[nr] |
| AMEX60DDU001032451 | AMEX60DDU001032451 |
| AMEX60DDU001004138 | AMEX60DDU001004138 |
| AMEX60DDU001018121 | AMEX60DDU001018121 |
| AMEX60DD018533 | AMEX60DD018533 |
| AMEX60DD001246 | LOC114447202[nr]\|COX5B[hs] |
| AMEX60DD012571 | LOC114141216[nr] |
| AMEX60DD038406 | AMEX60DD038406 |
| AMEX60DD006761 | ITPR2 |
| AMEX60DD051903 | UNC5B |
| AMEX60DD008287 | SLC38A2 |
| AMEX60DD051106 | PARPI_0000816[nr] |
| AMEX60DDU001013858 | LOC114595149[nr] |
| AMEX60DDU001002349 | ASZ78_009561[nr]\|SETX[hs] |
| AMEX60DD024475 | HNRNPUL1 |
| AMEX60DD049326 | ASZ78_000329[nr]\|MIPEP[hs] |
| AMEX60DD029465 | AMEX60DD029465 |
| AMEX60DDU001041796 | AMEX60DDU001041796 |
| AMEX60DD026166 | AMEX60DD026166 |
| AMEX60DD017009 | LOC101357242[nr]\|RPL23A[hs] |
| AMEX60DD029801 | AMEX60DD029801 |
| AMEX60DDU001040193 | AMEX60DDU001040193 |
| AMEX60DDU001024514 | AMEX60DDU001024514 |

| | |
| --- | --- |
| AMEX60DD024074 | AMEX60DD024074 |
| AMEX60DDU001032208 | AMEX60DDU001032208 |
| AMEX60DD041082 | AMEX60DD041082 |
| AMEX60DD032839 | EFHC1[nr]\|FLJ10466[hs] |
| AMEX60DD052082 | ZBTB40 |
| AMEX60DDU001036295 | PHYPO_G00144010[nr] |
| AMEX60DDU001010008 | AMEX60DDU001010008 |
| AMEX60DD019783 | NSUN4.S[nr]\|NSUN4[hs] |
| AMEX60DD052794 | N/A |
| AMEX60DD034639 | TMEM200A[nr] |
| AMEX60DD041997 | ZNF131 |
| AMEX60DD039674 | AMEX60DD039674 |
| AMEX60DDU001020118 | LOC109200410[nr] |
| AMEX60DD036442 | LOC108802349[nr]\|CAPN1[hs] |
| AMEX60DDU001004708 | NOL6[nr] |
| AMEX60DDU001025975 | AMEX60DDU001025975 |
| AMEX60DDU001016387 | AMEX60DDU001016387 |
| AMEX60DDU001011508 | AMEX60DDU001011508 |
| AMEX60DD005874 | ASZ78_001691[nr]\|TXNDC16[hs] |
| AMEX60DD012384 | AMEX60DD012384 |
| AMEX60DDU001021735 | AMEX60DDU001021735 |
| AMEX60DDU001034100 | AMEX60DDU001034100 |
| AMEX60DDU001026254 | AMEX60DDU001026254 |
| AMEX60DDU001040793 | AMEX60DDU001040793 |
| AMEX60DD004002 | VPS13C |
| AMEX60DD056766 | LOC108698306[nr] |
| AMEX60DDU001034372 | PARPI_0009866[nr] |
| AMEX60DDU001012156 | LOC106731944[nr] |
| AMEX60DDU001027097 | AMEX60DDU001027097 |
| AMEX60DDU001022059 | AMEX60DDU001022059 |
| AMEX60DDU001025384 | AMEX60DDU001025384 |
| AMEX60DDU001032502 | LOC108719082[nr] |
| AMEX60DD048068 | AMEX60DD048068 |
| AMEX60DDU001004008 | AMEX60DDU001004008 |
| AMEX60DDU001031391 | SH2B2[nr] |
| AMEX60DDU001021338 | AMEX60DDU001021338 |
| AMEX60DDU001041263 | AMEX60DDU001041263 |
| AMEX60DDU001033184 | AMEX60DDU001033184 |
| AMEX60DD020298 | PAM16[nr] |
| AMEX60DD035254 | AMEX60DD035254 |
| AMEX60DDU001028434 | AMEX60DDU001028434 |
| AMEX60DD008472 | AMEX60DD008472 |
| AMEX60DDU001003080 | AMEX60DDU001003080 |
| AMEX60DD017780 | DUS2 |
| AMEX60DD028639 | DLGAP4 |

| | |
|---|---|
| AMEX60DD002781 | UY3_13229[nr] |
| AMEX60DD014264 | AMEX60DD014264 |
| AMEX60DD014340 | AMEX60DD014340 |
| AMEX60DD015769 | AMEX60DD015769 |
| AMEX60DDU001001238 | AMEX60DDU001001238 |
| AMEX60DDU001016785 | AMEX60DDU001016785 |
| AMEX60DD022553 | LOC109084645[nr]\|DGKD[hs] |
| AMEX60DDU001001698 | AMEX60DDU001001698 |
| AMEX60DD006531 | ZFC3H1 |
| AMEX60DDU001033403 | AMEX60DDU001033403 |
| AMEX60DDU001011180 | AMEX60DDU001011180 |
| AMEX60DDU001032061 | IP6K3[nr] |
| AMEX60DDU001036021 | AMEX60DDU001036021 |
| AMEX60DD005423 | AMEX60DD005423 |
| AMEX60DDU001040595 | AMEX60DDU001040595 |
| AMEX60DDU001007903 | PARPI_0023747[nr] |
| AMEX60DD039201 | ZNF236[nr] |
| AMEX60DD049166 | OJAV_G00141280[nr] |
| AMEX60DDU001041672 | AMEX60DDU001041672 |
| AMEX60DD027016 | AMEX60DD027016 |
| AMEX60DDU001015374 | AMEX60DDU001015374 |
| AMEX60DDU001001805 | AMEX60DDU001001805 |
| AMEX60DD010149 | RARA[nr]\|BCOR-RARA[hs] |
| AMEX60DDU001011599 | AMEX60DDU001011599 |
| AMEX60DDU001028654 | AMEX60DDU001028654 |
| AMEX60DDU001013614 | AMEX60DDU001013614 |
| AMEX60DD040953 | PRDM9 |
| AMEX60DDU001021526 | AMEX60DDU001021526 |
| AMEX60DDU001038829 | AMEX60DDU001038829 |
| AMEX60DD008747 | NUDT3[nr] |
| AMEX60DD015908 | USF2 |
| AMEX60DD003543 | MAP2K1 |
| AMEX60DD034590 | AMEX60DD034590 |
| AMEX60DDU001017241 | AMEX60DDU001017241 |
| AMEX60DDU001015258 | AMEX60DDU001015258 |
| AMEX60DD027510 | NEURL2 |
| AMEX60DDU001019466 | AMEX60DDU001019466 |
| AMEX60DDU001029205 | AMEX60DDU001029205 |
| AMEX60DDU001029345 | AMEX60DDU001029345 |
| AMEX60DD004407 | DEAF1 |
| AMEX60DDU001007106 | AMEX60DDU001007106 |
| AMEX60DD054576 | DR999_PMT03801[nr]\|PITPNM3[hs] |
| AMEX60DD020576 | AMEX60DD020576 |
| AMEX60DDU001028112 | LOC107575093[nr] |
| AMEX60DDU001014896 | AMEX60DDU001014896 |

| | |
| --- | --- |
| AMEX60DDU001001718 | AMEX60DDU001001718 |
| AMEX60DDU001024443 | AMEX60DDU001024443 |
| AMEX60DDU001025447 | AMEX60DDU001025447 |
| AMEX60DD025771 | CPSF4 |
| AMEX60DD032265 | AMEX60DD032265 |
| AMEX60DD006469 | AMEX60DD006469 |
| AMEX60DDU001006300 | AMEX60DDU001006300 |
| AMEX60DDU001032971 | AMEX60DDU001032971 |
| AMEX60DDU001010982 | AMEX60DDU001010982 |
| AMEX60DDU001032736 | AMEX60DDU001032736 |
| AMEX60DDU001002971 | AMEX60DDU001002971 |
| AMEX60DDU001013720 | AMEX60DDU001013720 |
| AMEX60DDU001033166 | AMEX60DDU001033166 |
| AMEX60DDU001006375 | AMEX60DDU001006375 |
| AMEX60DDU001008493 | N311_00484[nr] |
| AMEX60DDU001041561 | AMEX60DDU001041561 |
| AMEX60DD017623 | LRP3 |
| AMEX60DD027607 | SLC13A3[hs] |
| AMEX60DDU001007263 | RTL1[hs] |
| AMEX60DDU001022179 | AMEX60DDU001022179 |
| AMEX60DDU001032574 | AMEX60DDU001032574 |
| AMEX60DDU001033173 | LOC112547749[nr] |
| AMEX60DDU001020347 | AMEX60DDU001020347 |
| AMEX60DD017191 | AMEX60DD017191 |
| AMEX60DDU001010947 | AMEX60DDU001010947 |
| AMEX60DD031904 | AMEX60DD031904 |
| AMEX60DD033800 | AMEX60DD033800 |
| AMEX60DDU001034147 | LOC112545154[nr] |
| AMEX60DDU001001512 | AMEX60DDU001001512 |
| AMEX60DDU001037232 | AMEX60DDU001037232 |
| AMEX60DD020721 | TRRAP |
| AMEX60DDU001028640 | KIAA0232 |
| AMEX60DD004923 | AV530_007983[nr]\|KIF3A[hs] |
| AMEX60DD015579 | AMEX60DD015579 |
| AMEX60DDU001008561 | Y1Q_0001821[nr] |
| AMEX60DD040845 | LOC114595149[nr] |
| AMEX60DDU001036633 | AMEX60DDU001036633 |
| AMEX60DD017265 | AMEX60DD017265 |
| AMEX60DD056702 | LOC115094349[nr] |
| AMEX60DD001125 | AMEX60DD001125 |
| AMEX60DDU001035988 | LOC116059065[nr] |
| AMEX60DD056791 | AMEX60DD056791 |
| AMEX60DD056793 | AMEX60DD056793 |
| AMEX60DDU001021348 | LOC115426258[nr]\|HARBI1[hs] |
| AMEX60DD042255 | CIB84_004640[nr]\|ERBIN[hs] |

| | |
| --- | --- |
| AMEX60DD040062 | AMEX60DD040062 |
| AMEX60DDU001022363 | AMEX60DDU001022363 |
| AMEX60DD046728 | NPM1[nr] |
| AMEX60DDU001027293 | AMEX60DDU001027293 |
| AMEX60DD028464 | D9C73_028124[nr] |
| AMEX60DDU001008502 | AMEX60DDU001008502 |
| AMEX60DD029286 | AMEX60DD029286 |
| AMEX60DD044203 | LOC104153430[nr]\|ADH1B[hs] |
| AMEX60DD055296 | PFKL |
| AMEX60DDU001026458 | LOC112547415[nr] |
| AMEX60DD047174 | LOC102869566[nr]\|BRWD1[hs] |
| AMEX60DD012672 | DNAJC18 |
| AMEX60DDU001032733 | AMEX60DDU001032733 |
| AMEX60DDU001039175 | AMEX60DDU001039175 |
| AMEX60DDU001039568 | AMEX60DDU001039568 |
| AMEX60DDU001023197 | AMEX60DDU001023197 |
| AMEX60DDU001031175 | LOC106536907[nr] |
| AMEX60DDU001033022 | AMEX60DDU001033022 |
| AMEX60DD033891 | GPR63 |
| AMEX60DD029402 | AMEX60DD029402 |
| AMEX60DDU001033728 | AMEX60DDU001033728 |
| AMEX60DD039155 | LOC102893089[nr] |
| AMEX60DDU001008307 | AMEX60DDU001008307 |
| AMEX60DD005066 | AMEX60DD005066 |
| AMEX60DDU001016909 | AMEX60DDU001016909 |
| AMEX60DDU001027029 | AMEX60DDU001027029 |
| AMEX60DD053201 | ATRNL1 |
| AMEX60DD018843 | GPR88 |
| AMEX60DDU001040576 | AMEX60DDU001040576 |
| AMEX60DDU001034001 | AMEX60DDU001034001 |
| AMEX60DDU001010232 | AMEX60DDU001010232 |
| AMEX60DDU001037499 | AMEX60DDU001037499 |
| AMEX60DDU001002802 | AMEX60DDU001002802 |
| AMEX60DDU001033991 | AMEX60DDU001033991 |
| AMEX60DD036539 | AMEX60DD036539 |
| AMEX60DDU001017399 | AMEX60DDU001017399 |
| AMEX60DDU001031778 | AMEX60DDU001031778 |
| AMEX60DDU001015815 | AMEX60DDU001015815 |
| AMEX60DDU001023236 | LOC112545658[nr] |
| AMEX60DD023094 | AMEX60DD023094 |
| AMEX60DDU001021605 | UY3_18610[nr]\|KIAA1702[hs] |
| AMEX60DD052698 | STK32C |
| AMEX60DDU001025127 | LOC112545447[nr] |
| AMEX60DDU001031049 | AMEX60DDU001031049 |
| AMEX60DDU001013483 | AMEX60DDU001013483 |

| | |
|---|---|
| AMEX60DD046399 | AMEX60DD046399 |
| AMEX60DD008300 | ANO6 |
| AMEX60DD013267 | AMEX60DD013267 |
| AMEX60DD046129 | THNSL2 |
| AMEX60DDU001017112 | AMEX60DDU001017112 |
| AMEX60DDU001029941 | AMEX60DDU001029941 |
| AMEX60DDU001029176 | AMEX60DDU001029176 |
| AMEX60DD029413 | ZNF79 |
| AMEX60DDU001017435 | AMEX60DDU001017435 |
| AMEX60DD003273 | AMEX60DD003273 |
| AMEX60DDU001004918 | HNRNPA1[nr] |
| AMEX60DDU001015855 | LOC112545658[nr] |
| AMEX60DDU001001271 | LOC112843268[nr] |
| AMEX60DD054796 | LOC113651754[nr] |
| AMEX60DDU001002080 | AMEX60DDU001002080 |
| AMEX60DDU001003666 | XELAEV_18029444MG[nr] |
| AMEX60DDU001009166 | AMEX60DDU001009166 |
| AMEX60DD023731 | AMEX60DD023731 |
| AMEX60DDU001026391 | AMEX60DDU001026391 |
| AMEX60DDU001019756 | AMEX60DDU001019756 |
| AMEX60DD042646 | CHD1 |
| AMEX60DD046847 | WARS2 |
| AMEX60DD005766 | LDLRAP1 |
| AMEX60DDU001023747 | AMEX60DDU001023747 |
| AMEX60DD024396 | EIF3K.S[nr]\|EIF3K[hs] |
| AMEX60DD040962 | AMEX60DD040962 |
| AMEX60DD003623 | LOC115074847[nr]\|TARS3[hs] |
| AMEX60DDU001037391 | AMEX60DDU001037391 |
| AMEX60DD021020 | AMEX60DD021020 |
| AMEX60DDU001008257 | AMEX60DDU001008257 |
| AMEX60DD048819 | KCTD12 |
| AMEX60DDU001029943 | AMEX60DDU001029943 |
| AMEX60DDU001011277 | AMEX60DDU001011277 |
| AMEX60DD008985 | AMEX60DD008985 |
| AMEX60DD046718 | AMEX60DD046718 |
| AMEX60DDU001018401 | LOC115371064[nr] |
| AMEX60DD015367 | LOC102453610[nr] |
| AMEX60DDU001014339 | AMEX60DDU001014339 |
| AMEX60DDU001012427 | AMEX60DDU001012427 |
| AMEX60DDU001020727 | AMEX60DDU001020727 |
| AMEX60DDU001008655 | AMEX60DDU001008655 |
| AMEX60DD025535 | LOC115463489[nr]\|MAGEG1[hs] |
| AMEX60DDU001005366 | AMEX60DDU001005366 |
| AMEX60DD002294 | FBXO45 |
| AMEX60DD036422 | AMEX60DD036422 |

| | |
|---|---|
| AMEX60DDU001041120 | AMEX60DDU001041120 |
| AMEX60DDU001000481 | AMEX60DDU001000481 |
| AMEX60DDU001000050 | AMEX60DDU001000050 |
| AMEX60DDU001030179 | LOC109951735[nr] |
| AMEX60DDU001031861 | AMEX60DDU001031861 |
| AMEX60DDU001016316 | LOC112543511[nr] |
| AMEX60DDU001039615 | LOC114789697[nr]\|ZNF420[hs] |
| AMEX60DDU001035044 | AMEX60DDU001035044 |
| AMEX60DDU001038629 | AMEX60DDU001038629 |
| AMEX60DDU001025951 | AMEX60DDU001025951 |
| AMEX60DDU001019826 | DPX16_13477[nr] |
| AMEX60DDU001019113 | AMEX60DDU001019113 |
| AMEX60DDU001028594 | AMEX60DDU001028594 |
| AMEX60DDU001008733 | AMEX60DDU001008733 |
| AMEX60DD016714 | AMEX60DD016714 |
| AMEX60DD029885 | AMEX60DD029885 |
| AMEX60DDU001023345 | AMEX60DDU001023345 |
| AMEX60DDU001011699 | D4764_01G0016460[nr] |
| AMEX60DDU001009404 | AMEX60DDU001009404 |
| AMEX60DDU001003788 | AMEX60DDU001003788 |
| AMEX60DD048005 | LOC102945770[nr]\|RANBP2[hs] |
| AMEX60DD053097 | RBM20 |
| AMEX60DDU001036905 | AMEX60DDU001036905 |
| AMEX60DDU001035957 | THAP2 |
| AMEX60DDU001038774 | MBOAT7 |
| AMEX60DD027332 | LOC105030464[nr]\|HMGB2[hs] |
| AMEX60DDU001030589 | LOC115075634[nr] |
| AMEX60DD047450 | AMEX60DD047450 |
| AMEX60DDU001001218 | AMEX60DDU001001218 |
| AMEX60DDU001019180 | AMEX60DDU001019180 |
| AMEX60DDU001017764 | LOC106733090[nr] |
| AMEX60DD055869 | AMEX60DD055869 |
| AMEX60DD004852 | LOC108784099[nr]\|OVCH2[hs] |
| AMEX60DDU001028658 | AMEX60DDU001028658 |
| AMEX60DDU001017465 | AMEX60DDU001017465 |
| AMEX60DDU001007821 | AMEX60DDU001007821 |
| AMEX60DDU001021889 | AMEX60DDU001021889 |
| AMEX60DD053083 | MXI1[nr] |
| AMEX60DDU001004294 | AMEX60DDU001004294 |
| AMEX60DD013037 | CHD3 |
| AMEX60DDU001015303 | LOC102354552[nr] |
| AMEX60DDU001016227 | AMEX60DDU001016227 |
| AMEX60DD026504 | AMEX60DD026504 |
| AMEX60DDU001017944 | AMEX60DDU001017944 |
| AMEX60DDU001016492 | AMEX60DDU001016492 |

| | |
| --- | --- |
| AMEX60DDU001001082 | AMEX60DDU001001082 |
| AMEX60DD003944 | PTPN9 |
| AMEX60DDU001037468 | UY3_00081[nr] |
| AMEX60DDU001003786 | AMEX60DDU001003786 |
| AMEX60DDU001017659 | LOC112545658[nr] |
| AMEX60DD040298 | EMC2 |
| AMEX60DD046763 | AMEX60DD046763 |
| AMEX60DDU001025140 | CCDC57[nr] |
| AMEX60DD046178 | AMEX60DD046178 |
| AMEX60DDU001026651 | LOC116219103[nr] |
| AMEX60DDU001002029 | AMEX60DDU001002029 |
| AMEX60DD055308 | KCTD18 |
| AMEX60DD047165 | LOC115470569[nr]\|SH3BGR[hs] |
| AMEX60DDU001018077 | AMEX60DDU001018077 |
| AMEX60DDU001037081 | AMEX60DDU001037081 |
| AMEX60DDU001030624 | PARPI_0007787[nr] |
| AMEX60DDU001000217 | AMEX60DDU001000217 |
| AMEX60DD020863 | AMEX60DD020863 |
| AMEX60DDU001028222 | AMEX60DDU001028222 |
| AMEX60DDU001032370 | LOC112846942[nr] |
| AMEX60DD045855 | DPX16_23792[nr] |
| AMEX60DDU001013430 | AMEX60DDU001013430 |
| AMEX60DD045689 | NWD2 |
| AMEX60DDU001010616 | AMEX60DDU001010616 |
| AMEX60DDU001040866 | LOC114593565[nr] |
| AMEX60DD029732 | LRP1 |
| AMEX60DDU001008394 | LOC115374818[nr] |
| AMEX60DDU001022007 | AMEX60DDU001022007 |
| AMEX60DDU001018092 | LOC108697507[nr] |
| AMEX60DDU001004547 | LOC107982642[nr] |
| AMEX60DD017999 | LOC115458798[nr] |
| AMEX60DDU001029415 | AMEX60DDU001029415 |
| AMEX60DD046884 | ATP1A1 |
| AMEX60DDU001010230 | DHX36.S[nr] |
| AMEX60DDU001010984 | AMEX60DDU001010984 |
| AMEX60DDU001004823 | AMEX60DDU001004823 |
| AMEX60DD006061 | AMEX60DD006061 |
| AMEX60DDU001016653 | AMEX60DDU001016653 |
| AMEX60DD036526 | TCTE1 |
| AMEX60DDU001029452 | AMEX60DDU001029452 |
| AMEX60DD017908 | SMG9 |
| AMEX60DD042490 | SSBP2 |
| AMEX60DD048502 | OFD1 |
| AMEX60DD038425 | CD83 |
| AMEX60DD022288 | AMEX60DD022288 |

| | |
|---|---|
| AMEX60DD044371 | RASSF6 |
| AMEX60DD051174 | LOC101931671[nr]\|CLSTN1[hs] |
| AMEX60DD001934 | LOC107982656[nr] |
| AMEX60DDU001011903 | AMEX60DDU001011903 |
| AMEX60DD004542 | AMEX60DD004542 |
| AMEX60DD008125 | AMEX60DD008125 |
| AMEX60DDU001003344 | AMEX60DDU001003344 |
| AMEX60DD035753 | AAES_163428[nr]\|DHRS9[hs] |
| AMEX60DD049770 | AMEX60DD049770 |
| AMEX60DD043439 | PLGRKT |
| AMEX60DD050732 | DBH |
| AMEX60DD010915 | AMEX60DD010915 |
| AMEX60DD044682 | ME1[nr]\|ME3[hs] |
| AMEX60DD039741 | SDR16C5 |
| AMEX60DDU001031811 | AMEX60DDU001031811 |
| AMEX60DDU001025534 | AMEX60DDU001025534 |
| AMEX60DDU001014118 | AMEX60DDU001014118 |
| AMEX60DDU001030148 | ROHU_010521[nr]\|HARBI1[hs] |
| AMEX60DDU001026757 | AMEX60DDU001026757 |
| AMEX60DD042256 | ERBIN |
| AMEX60DD028363 | AMEX60DD028363 |
| AMEX60DDU001022684 | AMEX60DDU001022684 |
| AMEX60DDU001002510 | AMEX60DDU001002510 |
| AMEX60DDU001027913 | AMEX60DDU001027913 |
| AMEX60DDU001029624 | AMEX60DDU001029624 |
| AMEX60DD055683 | MAP3K20 |
| AMEX60DDU001034481 | PDC.S[nr]\|HCG_1642748[hs] |
| AMEX60DDU001037291 | AMEX60DDU001037291 |
| AMEX60DD027807 | CLTB |
| AMEX60DDU001000513 | AMEX60DDU001000513 |
| AMEX60DD054158 | ANKFY1 |
| AMEX60DD000752 | AMEX60DD000752 |
| AMEX60DD009890 | AMEX60DD009890 |
| AMEX60DDU001020547 | AMEX60DDU001020547 |
| AMEX60DDU001035664 | AMEX60DDU001035664 |
| AMEX60DDU001015704 | AMEX60DDU001015704 |
| AMEX60DDU001035227 | AMEX60DDU001035227 |
| AMEX60DD041193 | LOC114205005[nr]\|ZNF420[hs] |
| AMEX60DD016544 | LOC115466520[nr]\|SULT2A1[hs] |
| AMEX60DDU001019411 | AMEX60DDU001019411 |
| AMEX60DDU001014716 | AMEX60DDU001014716 |
| AMEX60DD026593 | AMEX60DD026593 |
| AMEX60DDU001013960 | AMEX60DDU001013960 |
| AMEX60DD045741 | SMIM20 |
| AMEX60DD017784 | AMEX60DD017784 |

| | |
|---|---|
| AMEX60DDU001014148 | AMEX60DDU001014148 |
| AMEX60DDU001014091 | VMD2[nr] |
| AMEX60DD028557 | TRPC4AP |
| AMEX60DD040082 | AMEX60DD040082 |
| AMEX60DD015190 | AMEX60DD015190 |
| AMEX60DDU001018973 | LOC103281815[nr]\|RTL1[hs] |
| AMEX60DD004629 | LOC115468000[nr]\|PAWR[hs] |
| AMEX60DDU001023255 | AMEX60DDU001023255 |
| AMEX60DDU001009283 | AMEX60DDU001009283 |
| AMEX60DDU001028116 | AMEX60DDU001028116 |
| AMEX60DD050331 | IER5L |
| AMEX60DDU001006436 | AMEX60DDU001006436 |
| AMEX60DDU001002047 | AMEX60DDU001002047 |
| AMEX60DD003945 | SIN3A |
| AMEX60DD005267 | CHRM4 |
| AMEX60DD019367 | UBE2U |
| AMEX60DD030118 | DUI87_28971[nr]\|IGFN1[hs] |
| AMEX60DDU001003289 | AMEX60DDU001003289 |
| AMEX60DD056150 | CNTNAP5 |
| AMEX60DDU001001946 | LOC116037199[nr] |
| AMEX60DD034094 | LOC102384676[nr]\|POPDC3[hs] |
| AMEX60DDU001005748 | LOC112547415[nr] |
| AMEX60DDU001022240 | AMEX60DDU001022240 |
| AMEX60DD035031 | ZC3H6 |
| AMEX60DDU001004935 | UY3_13263[nr] |
| AMEX60DDU001015792 | AMEX60DDU001015792 |
| AMEX60DD028406 | LOC115094226[nr] |
| AMEX60DD025735 | LOC114595149[nr] |
| AMEX60DDU001014101 | AMEX60DDU001014101 |
| AMEX60DDU001015878 | AMEX60DDU001015878 |
| AMEX60DD041694 | AMEX60DD041694 |
| AMEX60DDU001010525 | AMEX60DDU001010525 |
| AMEX60DDU001006076 | AMEX60DDU001006076 |
| AMEX60DDU001023282 | AMEX60DDU001023282 |
| AMEX60DDU001042105 | AMEX60DDU001042105 |
| AMEX60DDU001029386 | AMEX60DDU001029386 |
| AMEX60DD006085 | ZBTB8B[nr]\|ZBTB8[hs] |
| AMEX60DD046489 | LOC108415604[nr]\|PRDM9[hs] |
| AMEX60DD029498 | AMEX60DD029498 |
| AMEX60DD010937 | DHX16 |
| AMEX60DDU001006851 | AV530_004636[nr]\|PDLIM2[hs] |
| AMEX60DDU001027053 | AMEX60DDU001027053 |
| AMEX60DD023099 | LYPA_23C011652[nr]\|ZNF432[hs] |
| AMEX60DDU001003959 | AMEX60DDU001003959 |
| AMEX60DD055264 | LOC112547415[nr] |

| | |
|---|---|
| AMEX60DDU001005523 | LOC112546540[nr] |
| AMEX60DD037239 | SEPTIN6 |
| AMEX60DD040990 | LOC103211298[nr]\|PRDM9[hs] |
| AMEX60DDU001038201 | AMEX60DDU001038201 |
| AMEX60DDU001042245 | LOC112545447[nr] |
| AMEX60DD034702 | SOGA3 |
| AMEX60DD056780 | LOC113575404[nr] |
| AMEX60DDU001025184 | AMEX60DDU001025184 |
| AMEX60DD002582 | AMEX60DD002582 |
| AMEX60DD013949 | NR2C2AP |
| AMEX60DD021467 | AB205_0002850[nr]\|ERCC4[hs] |
| AMEX60DD009091 | AMEX60DD009091 |
| AMEX60DD040887 | AMEX60DD040887 |
| AMEX60DD034248 | RPS12 |
| AMEX60DDU001017978 | AMEX60DDU001017978 |
| AMEX60DDU001021066 | AMEX60DDU001021066 |
| AMEX60DDU001030238 | XELAEV_18007537MG[nr] |
| AMEX60DD030807 | AMEX60DD030807 |
| AMEX60DDU001031106 | AMEX60DDU001031106 |
| AMEX60DDU001039377 | UY3_18610[nr] |
| AMEX60DD009878 | FZD2 |
| AMEX60DDU001005977 | D4764_06G0008140[nr] |
| AMEX60DD037868 | RAB33A |
| AMEX60DD016979 | AMEX60DD016979 |
| AMEX60DD039800 | NKAIN3 |
| AMEX60DD054922 | SMYD4 |
| AMEX60DDU001042079 | LOC112545447[nr] |
| AMEX60DDU001017658 | AMEX60DDU001017658 |
| AMEX60DDU001026913 | PEG10[nr]\|RTL1[hs] |
| AMEX60DDU001005547 | AMEX60DDU001005547 |
| AMEX60DD007776 | UHRF1BP1L |
| AMEX60DD018553 | AMEX60DD018553 |
| AMEX60DD003021 | ARMC9 |
| AMEX60DDU001034615 | AMEX60DDU001034615 |
| AMEX60DD018832 | GM10858[nr] |
| AMEX60DD047876 | NAXD |
| AMEX60DD055619 | AB205_0008660[nr]\|ATP5MC3[hs] |
| AMEX60DD048577 | NLGN4X |
| AMEX60DD012950 | CTDNEP1 |
| AMEX60DDU001041303 | AMEX60DDU001041303 |
| AMEX60DD046968 | USF3 |
| AMEX60DDU001021059 | AMEX60DDU001021059 |
| AMEX60DDU001000375 | AMEX60DDU001000375 |
| AMEX60DD032945 | LOC115088101[nr] |
| AMEX60DDU001027129 | LOC106705246[nr] |

| | |
|---|---|
| AMEX60DD019997 | LOC115100313[nr]\|SELENOP[hs] |
| AMEX60DDU001010188 | AMEX60DDU001010188 |
| AMEX60DD022838 | N/A |
| AMEX60DD003418 | AMEX60DD003418 |
| AMEX60DDU001035176 | VMD2[nr] |
| AMEX60DD025950 | ATPAF2 |
| AMEX60DDU001004924 | AMEX60DDU001004924 |
| AMEX60DD053584 | AMEX60DD053584 |
| AMEX60DD030332 | AMEX60DD030332 |
| AMEX60DDU001000352 | AMEX60DDU001000352 |
| AMEX60DDU001032919 | AMEX60DDU001032919 |
| AMEX60DD056149 | CNTNAP5 |
| AMEX60DD053760 | FDXACB1 |
| AMEX60DDU001007251 | AMEX60DDU001007251 |
| AMEX60DD039313 | RTTN |
| AMEX60DD054871 | N/A |
| AMEX60DDU001004505 | PNO1 |
| AMEX60DDU001041077 | AMEX60DDU001041077 |
| AMEX60DD023585 | LOC113178849[nr]\|SETMAR[hs] |
| AMEX60DD015229 | AB205_0196140[nr]\|CCT3[hs] |
| AMEX60DD055143 | AMEX60DD055143 |
| AMEX60DDU001018925 | LOC115097463[nr] |
| AMEX60DDU001010751 | EDIL3 |
| AMEX60DDU001014219 | LOC110073471[nr] |
| AMEX60DD048621 | AMEX60DD048621 |
| AMEX60DDU001014319 | AMEX60DDU001014319 |
| AMEX60DD011108 | LOC104044617[nr]\|TECPR2[hs] |
| AMEX60DDU001023654 | AMEX60DDU001023654 |
| AMEX60DDU001012886 | AMEX60DDU001012886 |
| AMEX60DDU001013181 | LOC115471062[nr] |
| AMEX60DD052456 | ADO |
| AMEX60DD049049 | LACC1 |
| AMEX60DD032931 | ENPP5 |
| AMEX60DDU001003698 | AMEX60DDU001003698 |
| AMEX60DDU001018316 | AMEX60DDU001018316 |
| AMEX60DD051115 | AMEX60DD051115 |
| AMEX60DD026347 | AMEX60DD026347 |
| AMEX60DDU001036146 | D9C73_028124[nr] |
| AMEX60DD012780 | POL[nr] |
| AMEX60DD023772 | POL[nr] |
| AMEX60DD026177 | LOC115460731[nr]\|ZNF226[hs] |
| AMEX60DD018351 | ITPA[nr] |
| AMEX60DDU001019669 | AMEX60DDU001019669 |
| AMEX60DDU001003593 | LOC106732794[nr] |
| AMEX60DD050417 | RPS12 |

| | |
|---|---|
| AMEX60DD025489 | GPKOW |
| AMEX60DDU001013264 | AMEX60DDU001013264 |
| AMEX60DDU001020153 | LOC104073375[nr]\|GUSB[hs] |
| AMEX60DD011018 | ZBTB25 |
| AMEX60DD020875 | E4F1 |
| AMEX60DDU001024036 | AMEX60DDU001024036 |
| AMEX60DDU001016140 | AMEX60DDU001016140 |
| AMEX60DDU001006526 | GOLM2 |
| AMEX60DD010325 | FNTA[nr] |
| AMEX60DDU001008783 | AMEX60DDU001008783 |
| AMEX60DDU001032848 | AMEX60DDU001032848 |
| AMEX60DDU001018649 | AMEX60DDU001018649 |
| AMEX60DD017562 | AMEX60DD017562 |
| AMEX60DDU001024958 | AMEX60DDU001024958 |
| AMEX60DD039541 | BAYA_14209[nr] |
| AMEX60DDU001001627 | LOC115079566[nr]\|ACSBG2[hs] |
| AMEX60DDU001022596 | AMEX60DDU001022596 |
| AMEX60DDU001034981 | LOC115080906[nr] |
| AMEX60DDU001022215 | DPX16_23792[nr]\|ENV[hs] |
| AMEX60DD003390 | CRTC3 |
| AMEX60DDU001034329 | AMEX60DDU001034329 |
| AMEX60DDU001017217 | AMEX60DDU001017217 |
| AMEX60DDU001031178 | AMEX60DDU001031178 |
| AMEX60DDU001031453 | AMEX60DDU001031453 |
| AMEX60DD040743 | LOC108801327[nr]\|FBN3[hs] |
| AMEX60DDU001040839 | AMEX60DDU001040839 |
| AMEX60DDU001002635 | AMEX60DDU001002635 |
| AMEX60DDU001042257 | LOC101944505[nr] |
| AMEX60DD012383 | LOC114789697[nr]\|ZSCAN2[hs] |
| AMEX60DDU001012701 | LOC102461666[nr] |
| AMEX60DDU001011892 | AMEX60DDU001011892 |
| AMEX60DDU001011928 | LOC109061345[nr] |
| AMEX60DDU001027206 | AMEX60DDU001027206 |
| AMEX60DDU001002105 | AMEX60DDU001002105 |
| AMEX60DDU001006269 | AMEX60DDU001006269 |
| AMEX60DDU001004183 | AMEX60DDU001004183 |
| AMEX60DDU001024054 | AMEX60DDU001024054 |
| AMEX60DDU001006163 | XELAEV_18005994MG[nr] |
| AMEX60DDU001033067 | AMEX60DDU001033067 |
| AMEX60DD002609 | LOC114789697[nr]\|ZNF420[hs] |
| AMEX60DD003698 | MYO5C |
| AMEX60DD006662 | LOC106702273[nr] |
| AMEX60DD047820 | MITD1 |
| AMEX60DD042504 | EDIL3 |
| AMEX60DDU001015356 | LOC114021760[nr] |

| | |
|---|---|
| AMEX60DDU001015018 | AMEX60DDU001015018 |
| AMEX60DDU001012591 | LOC102461666[nr] |
| AMEX60DDU001015058 | AMEX60DDU001015058 |
| AMEX60DD049535 | AMEX60DD049535 |
| AMEX60DD040561 | AMEX60DD040561 |
| AMEX60DD008152 | AMEX60DD008152 |
| AMEX60DDU001031031 | AMEX60DDU001031031 |
| AMEX60DD008760 | AMEX60DD008760 |
| AMEX60DD004871 | SPON1[nr] |
| AMEX60DDU001030659 | AMEX60DDU001030659 |
| AMEX60DD019372 | LOC115460730[nr] |
| AMEX60DD045458 | MTUS1 |
| AMEX60DDU001003596 | AMEX60DDU001003596 |
| AMEX60DDU001003210 | HGFAC[nr] |
| AMEX60DDU001009253 | AMEX60DDU001009253 |
| AMEX60DD014230 | AMEX60DD014230 |
| AMEX60DDU001022974 | AMEX60DDU001022974 |
| AMEX60DDU001010210 | LOC115084588[nr] |
| AMEX60DD019574 | AMEX60DD019574 |
| AMEX60DDU001028531 | AMEX60DDU001028531 |
| AMEX60DDU001028835 | AMEX60DDU001028835 |
| AMEX60DD012817 | AMEX60DD012817 |
| AMEX60DDU001010859 | AMEX60DDU001010859 |
| AMEX60DD020928 | LOC115088534[nr]\|HARBI1[hs] |
| AMEX60DD008220 | MSRB3 |
| AMEX60DD010840 | LOC114595149[nr] |
| AMEX60DD012752 | AMEX60DD012752 |
| AMEX60DD014469 | AMEX60DD014469 |
| AMEX60DD016716 | AMEX60DD016716 |
| AMEX60DDU001018531 | AMEX60DDU001018531 |
| AMEX60DDU001026881 | AMEX60DDU001026881 |
| AMEX60DDU001020066 | AMEX60DDU001020066 |
| AMEX60DDU001038777 | AMEX60DDU001038777 |
| AMEX60DDU001008481 | AMEX60DDU001008481 |
| AMEX60DD047968 | BEND2 |
| AMEX60DD055506 | LOC106892218[nr]\|USP40[hs] |
| AMEX60DDU001027401 | AMEX60DDU001027401 |
| AMEX60DDU001037878 | AMEX60DDU001037878 |
| AMEX60DD008258 | METAP2 |
| AMEX60DD024127 | LOC107301753[nr]\|MAPKAPK3[hs] |
| AMEX60DDU001022148 | AMEX60DDU001022148 |
| AMEX60DDU001002772 | AMEX60DDU001002772 |
| AMEX60DD051612 | YBX1 |
| AMEX60DDU001013462 | DPX16_19998[nr]\|PEG10[hs] |
| AMEX60DD026076 | CDC25A |

| | |
|---|---|
| AMEX60DD029484 | AMEX60DD029484 |
| AMEX60DDU001003725 | AMEX60DDU001003725 |
| AMEX60DD029616 | SLC11A2 |
| AMEX60DDU001001420 | AMEX60DDU001001420 |
| AMEX60DDU001023931 | AMEX60DDU001023931 |
| AMEX60DDU001033313 | AMEX60DDU001033313 |
| AMEX60DDU001024900 | AMEX60DDU001024900 |
| AMEX60DD023956 | LOC106702273[nr]\|LOC105377641[hs] |
| AMEX60DD055165 | COL3A1 |
| AMEX60DD041687 | CUNH18ORF25[nr]\|C18ORF25[hs] |
| AMEX60DD051464 | PLEKHG5 |
| AMEX60DD037085 | ATRX[nr] |
| AMEX60DDU001005337 | SMC3[hs] |
| AMEX60DD000696 | ERP29 |
| AMEX60DD053560 | AMEX60DD053560 |
| AMEX60DD028487 | AMEX60DD028487 |
| AMEX60DD024392 | AMEX60DD024392 |
| AMEX60DDU001015884 | AMEX60DDU001015884 |
| AMEX60DDU001041397 | AMEX60DDU001041397 |
| AMEX60DD056642 | LOC114789697[nr]\|ZNF551[hs] |
| AMEX60DD020386 | AMEX60DD020386 |
| AMEX60DDU001028848 | AMEX60DDU001028848 |
| AMEX60DDU001003869 | AMEX60DDU001003869 |
| AMEX60DDU001030936 | AMEX60DDU001030936 |
| AMEX60DDU001035483 | LOC115108710[nr] |
| AMEX60DDU001019365 | AMEX60DDU001019365 |
| AMEX60DD019556 | HSPB11 |
| AMEX60DD029018 | LOC105731160[nr] |
| AMEX60DDU001007342 | AMEX60DDU001007342 |
| AMEX60DD027805 | HIGD2A |
| AMEX60DD040149 | AMEX60DD040149 |
| AMEX60DDU001032912 | ROHU_007131[nr] |
| AMEX60DDU001018784 | AMEX60DDU001018784 |
| AMEX60DDU001021351 | AMEX60DDU001021351 |
| AMEX60DDU001018340 | AMEX60DDU001018340 |
| AMEX60DD054255 | LIMK1 |
| AMEX60DD010652 | LOC115468282[nr]\|TRIM39[hs] |
| AMEX60DDU001017630 | SLC2A11.3.S[nr] |
| AMEX60DD013593 | AMEX60DD013593 |
| AMEX60DDU001039391 | AMEX60DDU001039391 |
| AMEX60DDU001025313 | AMEX60DDU001025313 |
| AMEX60DDU001036303 | FAM76B |
| AMEX60DD041584 | AMEX60DD041584 |
| AMEX60DDU001024551 | AMEX60DDU001024551 |
| AMEX60DDU001037492 | UY3_09865[nr] |

| | |
|---|---|
| AMEX60DDU001027615 | AMEX60DDU001027615 |
| AMEX60DD033080 | AMEX60DD033080 |
| AMEX60DDU001030232 | AMEX60DDU001030232 |
| AMEX60DDU001013937 | AMEX60DDU001013937 |
| AMEX60DDU001026104 | AMEX60DDU001026104 |
| AMEX60DDU001000886 | AMEX60DDU001000886 |
| AMEX60DDU001000465 | AMEX60DDU001000465 |
| AMEX60DD004036 | AMEX60DD004036 |
| AMEX60DD046576 | AMEX60DD046576 |
| AMEX60DD010062 | EOD39_3682[nr]\|LOC100505836[hs] |
| AMEX60DD006885 | DDX11[nr] |
| AMEX60DDU001038123 | LOC102461666[nr] |
| AMEX60DD005018 | AMEX60DD005018 |
| AMEX60DDU001036396 | AMEX60DDU001036396 |
| AMEX60DD022156 | RPP38 |
| AMEX60DD048600 | DR999_PMT02045[nr] |
| AMEX60DDU001024271 | AMEX60DDU001024271 |
| AMEX60DDU001040234 | AMEX60DDU001040234 |
| AMEX60DDU001012687 | LOC112545447[nr] |
| AMEX60DD030083 | AMEX60DD030083 |
| AMEX60DDU001037520 | AMEX60DDU001037520 |
| AMEX60DD051322 | LOC106541292[nr]\|PRKCZ[hs] |
| AMEX60DD034787 | NKAIN2[hs] |
| AMEX60DDU001025457 | AMEX60DDU001025457 |
| AMEX60DD012378 | LOC114789635[nr] |
| AMEX60DD027687 | ZNF335 |
| AMEX60DD000730 | SART3 |
| AMEX60DD043649 | CLDN23 |
| AMEX60DD032828 | FDFT1 |
| AMEX60DD038034 | NPSR1 |
| AMEX60DDU001025910 | AMEX60DDU001025910 |
| AMEX60DD005790 | LOC115361035[nr] |
| AMEX60DD043055 | AMEX60DD043055 |
| AMEX60DDU001036275 | LOC101944505[nr] |
| AMEX60DD015826 | CNEP1R1 |
| AMEX60DDU001027360 | CCDC57[nr] |
| AMEX60DDU001021389 | AMEX60DDU001021389 |
| AMEX60DDU001024747 | AMEX60DDU001024747 |
| AMEX60DDU001008840 | PARPI_0009866[nr] |
| AMEX60DD017459 | KMT5C.L[nr]\|KMT5C[hs] |
| AMEX60DDU001037971 | AMEX60DDU001037971 |
| AMEX60DD034662 | URB2 |
| AMEX60DDU001006822 | AMEX60DDU001006822 |
| AMEX60DD024804 | AMEX60DD024804 |
| AMEX60DDU001032862 | AMEX60DDU001032862 |

| | |
|---|---|
| AMEX60DDU001040231 | AMEX60DDU001040231 |
| AMEX60DDU001011457 | LOC101944505[nr] |
| AMEX60DDU001009881 | AMEX60DDU001009881 |
| AMEX60DD039726 | XKR4 |
| AMEX60DD027180 | COX4I2[nr] |
| AMEX60DD039910 | RDH10 |
| AMEX60DDU001003983 | PARPI_0031788[nr] |
| AMEX60DDU001014902 | LOC102461666[nr] |
| AMEX60DD051828 | LOC112543511[nr] |
| AMEX60DDU001008882 | AMEX60DDU001008882 |
| AMEX60DDU001019569 | AMEX60DDU001019569 |
| AMEX60DD040514 | ADCY8[hs] |
| AMEX60DD047727 | AMEX60DD047727 |
| AMEX60DD019937 | IPP |
| AMEX60DDU001027601 | AMEX60DDU001027601 |
| AMEX60DDU001011491 | LOC115088534[nr]\|HARBI1[hs] |
| AMEX60DD015297 | AMEX60DD015297 |
| AMEX60DD017130 | AMEX60DD017130 |
| AMEX60DD017637 | AMEX60DD017637 |
| AMEX60DD018336 | AMEX60DD018336 |
| AMEX60DDU001026941 | AMEX60DDU001026941 |
| AMEX60DDU001009358 | AMEX60DDU001009358 |
| AMEX60DDU001035153 | AMEX60DDU001035153 |
| AMEX60DDU001039550 | AMEX60DDU001039550 |
| AMEX60DDU001027789 | AMEX60DDU001027789 |
| AMEX60DD016507 | ATG12 |
| AMEX60DD015094 | KCNN3[nr] |
| AMEX60DD010198 | COPZ2 |
| AMEX60DD042713 | AMEX60DD042713 |
| AMEX60DDU001041209 | AMEX60DDU001041209 |
| AMEX60DDU001021842 | AMEX60DDU001021842 |
| AMEX60DD018992 | AMEX60DD018992 |
| AMEX60DD024081 | AMEX60DD024081 |
| AMEX60DD012459 | AMEX60DD012459 |
| AMEX60DD035740 | AMEX60DD035740 |
| AMEX60DD024006 | AMEX60DD024006 |
| AMEX60DD040618 | AMEX60DD040618 |
| AMEX60DDU001029735 | AMEX60DDU001029735 |
| AMEX60DD031204 | LOC112105506[nr]\|ABCA9[hs] |
| AMEX60DDU001004063 | AMEX60DDU001004063 |
| AMEX60DDU001021106 | AMEX60DDU001021106 |
| AMEX60DDU001037191 | A6R68_07673[nr]\|RAB11FIP2[hs] |
| AMEX60DDU001018086 | XELAEV_18005707MG[nr] |
| AMEX60DDU001008324 | AMEX60DDU001008324 |
| AMEX60DD026099 | AMEX60DD026099 |

| | |
|---|---|
| AMEX60DDU001040124 | AMEX60DDU001040124 |
| AMEX60DDU001004081 | LOC112545447[nr] |
| AMEX60DD027688 | LOC115098157[nr] |
| AMEX60DD029533 | LOC112547415[nr] |
| AMEX60DDU001002888 | AMEX60DDU001002888 |
| AMEX60DDU001012174 | AMEX60DDU001012174 |
| AMEX60DDU001006940 | AMEX60DDU001006940 |
| AMEX60DDU001028559 | LOC113138288[nr] |
| AMEX60DD041137 | LOC108803450[nr]\|ZNF268[hs] |
| AMEX60DDU001027603 | AMEX60DDU001027603 |
| AMEX60DD035290 | MTR |
| AMEX60DD047412 | JAM2 |
| AMEX60DD056763 | LOC102929739[nr]\|ZNF300[hs] |
| AMEX60DDU001028211 | LOC109200410[nr]\|LOC105373926[hs] |
| AMEX60DD041245 | AMEX60DD041245 |
| AMEX60DDU001004536 | AMEX60DDU001004536 |
| AMEX60DDU001000290 | ANKRD28 |
| AMEX60DDU001003049 | AMEX60DDU001003049 |
| AMEX60DDU001006967 | LOC111194149[nr] |
| AMEX60DDU001039653 | LOC108715343[nr] |
| AMEX60DDU001012021 | LOC106702273[nr] |
| AMEX60DD007880 | AMEX60DD007880 |
| AMEX60DD003340 | VPS33B[nr] |
| AMEX60DDU001009720 | LOC116219103[nr] |
| AMEX60DDU001010199 | AMEX60DDU001010199 |
| AMEX60DD040421 | TBC1D31 |
| AMEX60DD017420 | LOC115080964[nr]\|CD82[hs] |
| AMEX60DDU001024222 | VMD2[nr] |
| AMEX60DDU001041423 | AMEX60DDU001041423 |
| AMEX60DDU001025724 | AMEX60DDU001025724 |
| AMEX60DD015406 | ARL2BP[nr] |
| AMEX60DDU001017584 | IP6K3[nr] |
| AMEX60DD042716 | DR999_PMT03894[nr]\|PJA2[hs] |
| AMEX60DD041056 | LOC108719454[nr] |
| AMEX60DD031620 | XAB2 |
| AMEX60DDU001024753 | AMEX60DDU001024753 |
| AMEX60DDU001022850 | AMEX60DDU001022850 |
| AMEX60DD015060 | C14H1ORF189[nr] |
| AMEX60DDU001041430 | AMEX60DDU001041430 |
| AMEX60DD009522 | LOC115458015[nr] |
| AMEX60DD043107 | VLDLR |
| AMEX60DDU001000345 | AMEX60DDU001000345 |
| AMEX60DD052800 | AMEX60DD052800 |
| AMEX60DD040446 | FAM91A1 |
| AMEX60DDU001008317 | AMEX60DDU001008317 |

| | |
|---|---|
| AMEX60DD022029 | AMEX60DD022029 |
| AMEX60DD014014 | CHERP |
| AMEX60DD017817 | CUNH16ORF70[nr]\|C16ORF70[hs] |
| AMEX60DDU001008745 | AMEX60DDU001008745 |
| AMEX60DDU001022657 | AMEX60DDU001022657 |
| AMEX60DD026970 | AMEX60DD026970 |
| AMEX60DD035877 | AMEX60DD035877 |
| AMEX60DD001684 | ROHU_026682[nr] |
| AMEX60DDU001003689 | AMEX60DDU001003689 |
| AMEX60DDU001035015 | AMEX60DDU001035015 |
| AMEX60DD020199 | PRDM9 |
| AMEX60DDU001017529 | UY3_00081[nr] |
| AMEX60DDU001018144 | AMEX60DDU001018144 |
| AMEX60DD002610 | LOC115388170[nr] |
| AMEX60DDU001000881 | LOC114021760[nr]\|LOC105379356[hs] |
| AMEX60DDU001021267 | AMEX60DDU001021267 |
| AMEX60DDU001011469 | AMEX60DDU001011469 |
| AMEX60DDU001009695 | AMEX60DDU001009695 |
| AMEX60DDU001038669 | AMEX60DDU001038669 |
| AMEX60DDU001020953 | VMD2[nr] |
| AMEX60DD051291 | LOC115456518[nr] |
| AMEX60DDU001036877 | AMEX60DDU001036877 |
| AMEX60DD015370 | TK2 |
| AMEX60DDU001036033 | AMEX60DDU001036033 |
| AMEX60DDU001009237 | AMEX60DDU001009237 |
| AMEX60DDU001035881 | AMEX60DDU001035881 |
| AMEX60DDU001003921 | AMEX60DDU001003921 |
| AMEX60DD040065 | AMEX60DD040065 |
| AMEX60DDU001036815 | AMEX60DDU001036815 |
| AMEX60DDU001041117 | AMEX60DDU001041117 |
| AMEX60DD019910 | AMEX60DD019910 |
| AMEX60DD003008 | AMEX60DD003008 |
| AMEX60DDU001008684 | AMEX60DDU001008684 |
| AMEX60DDU001020969 | AMEX60DDU001020969 |
| AMEX60DD046849 | AB205_0003410[nr]\|HAO2[hs] |
| AMEX60DD017010 | NOB1 |
| AMEX60DD029364 | TRIOBP |
| AMEX60DDU001010575 | LOC107983321[nr] |
| AMEX60DDU001039390 | AMEX60DDU001039390 |
| AMEX60DDU001012963 | AMEX60DDU001012963 |
| AMEX60DDU001030671 | AMEX60DDU001030671 |
| AMEX60DD046892 | AMEX60DD046892 |
| AMEX60DDU001010804 | AMEX60DDU001010804 |
| AMEX60DDU001023208 | AMEX60DDU001023208 |
| AMEX60DD021312 | DNAJC19 |

| | |
|---|---|
| AMEX60DDU001020900 | AMEX60DDU001020900 |
| AMEX60DD006524 | PTPRR |
| AMEX60DDU001022473 | AMEX60DDU001022473 |
| AMEX60DDU001035165 | AMEX60DDU001035165 |
| AMEX60DDU001007948 | AMEX60DDU001007948 |
| AMEX60DDU001024606 | AMEX60DDU001024606 |
| AMEX60DD055722 | XIRP2 |
| AMEX60DD009495 | LOC115077145[nr] |
| AMEX60DD003230 | AB205_0215530[nr]\|ATP13A4[hs] |
| AMEX60DDU001036708 | AMEX60DDU001036708 |
| AMEX60DDU001003631 | AMEX60DDU001003631 |
| AMEX60DDU001001660 | EOD39_21195[nr]\|ACSBG2[hs] |
| AMEX60DD003545 | LCTL |
| AMEX60DDU001041893 | AMEX60DDU001041893 |
| AMEX60DDU001009276 | AMEX60DDU001009276 |
| AMEX60DD014729 | AMEX60DD014729 |
| AMEX60DDU001013603 | AMEX60DDU001013603 |
| AMEX60DDU001035199 | AMEX60DDU001035199 |
| AMEX60DDU001024329 | AMEX60DDU001024329 |
| AMEX60DDU001034157 | AMEX60DDU001034157 |
| AMEX60DDU001037516 | AMEX60DDU001037516 |
| AMEX60DD012789 | AMEX60DD012789 |
| AMEX60DD014477 | AMEX60DD014477 |
| AMEX60DD016568 | AMEX60DD016568 |
| AMEX60DD016781 | AMEX60DD016781 |
| AMEX60DD024193 | HSD17B12 |
| AMEX60DD051944 | GRID1 |
| AMEX60DD016296 | MED25.L[nr]\|MED25[hs] |
| AMEX60DDU001027275 | AMEX60DDU001027275 |
| AMEX60DDU001010938 | AMEX60DDU001010938 |
| AMEX60DD011324 | EVL |
| AMEX60DDU001012025 | AB205_0000770[nr]\|GTF2I[hs] |
| AMEX60DD017194 | AMEX60DD017194 |
| AMEX60DDU001020552 | AMEX60DDU001020552 |
| AMEX60DD017521 | AMEX60DD017521 |
| AMEX60DDU001007940 | AMEX60DDU001007940 |
| AMEX60DD040219 | AMEX60DD040219 |
| AMEX60DDU001040009 | AMEX60DDU001040009 |
| AMEX60DDU001009549 | LOC112543511[nr] |
| AMEX60DD024467 | B9D2 |
| AMEX60DDU001024945 | AMEX60DDU001024945 |
| AMEX60DD029468 | AMEX60DD029468 |
| AMEX60DD036280 | AMEX60DD036280 |
| AMEX60DDU001039084 | AMEX60DDU001039084 |
| AMEX60DD047232 | LOC114689098[nr]\|CBR1[hs] |

| | |
|---|---|
| AMEX60DDU001017650 | AMEX60DDU001017650 |
| AMEX60DD034664 | ABCB10[nr] |
| AMEX60DDU001019907 | AMEX60DDU001019907 |
| AMEX60DDU001035622 | ROHU_035623[nr] |
| AMEX60DD033679 | LOC115370481[nr]\|HARBI1[hs] |
| AMEX60DDU001002778 | AMEX60DDU001002778 |
| AMEX60DD042855 | AMEX60DD042855 |
| AMEX60DD042397 | GFM2 |
| AMEX60DDU001039570 | AMEX60DDU001039570 |
| AMEX60DDU001016059 | LOC115396492[nr] |
| AMEX60DDU001012807 | AMEX60DDU001012807 |
| AMEX60DD035804 | NDUFAF5 |
| AMEX60DDU001024720 | AMEX60DDU001024720 |
| AMEX60DDU001041141 | MMAA |
| AMEX60DDU001036311 | AMEX60DDU001036311 |
| AMEX60DD013294 | DYHC_6[nr] |
| AMEX60DD052241 | TMEM254 |
| AMEX60DDU001038805 | AMEX60DDU001038805 |
| AMEX60DD038130 | AMEX60DD038130 |
| AMEX60DDU001020450 | AMEX60DDU001020450 |
| AMEX60DDU001041337 | AMEX60DDU001041337 |
| AMEX60DDU001026155 | AMEX60DDU001026155 |
| AMEX60DDU001020410 | AMEX60DDU001020410 |
| AMEX60DDU001001410 | LOC115374014[nr]\|ERV3-2[hs] |
| AMEX60DDU001014392 | AMEX60DDU001014392 |
| AMEX60DD002429 | AMEX60DD002429 |
| AMEX60DDU001025738 | AMEX60DDU001025738 |
| AMEX60DDU001012046 | AMEX60DDU001012046 |
| AMEX60DD034661 | AFDN |
| AMEX60DDU001025658 | AMEX60DDU001025658 |
| AMEX60DDU001010028 | AMEX60DDU001010028 |
| AMEX60DD014644 | ELAVL1 |
| AMEX60DDU001002634 | AMEX60DDU001002634 |
| AMEX60DDU001012890 | AMEX60DDU001012890 |
| AMEX60DDU001022768 | AMEX60DDU001022768 |
| AMEX60DDU001008775 | AMEX60DDU001008775 |
| AMEX60DDU001000186 | AMEX60DDU001000186 |
| AMEX60DDU001035267 | LOC102934264[nr] |
| AMEX60DDU001012705 | AMEX60DDU001012705 |
| AMEX60DD025963 | PEMT |
| AMEX60DDU001030678 | LOC109951735[nr] |
| AMEX60DDU001031236 | AMEX60DDU001031236 |
| AMEX60DD038555 | C2H5ORF22[nr]\|C5ORF22[hs] |
| AMEX60DDU001034671 | AMEX60DDU001034671 |
| AMEX60DDU001034170 | LOC110073471[nr] |

| | |
| --- | --- |
| AMEX60DD023336 | PRKAR2A |
| AMEX60DDU001016932 | LOC112545658[nr] |
| AMEX60DDU001012755 | AMEX60DDU001012755 |
| AMEX60DD016968 | IST1 |
| AMEX60DDU001004565 | AMEX60DDU001004565 |
| AMEX60DDU001003547 | AMEX60DDU001003547 |
| AMEX60DD046005 | FAM193A |
| AMEX60DDU001017938 | L1TD1-LIKE[nr] |
| AMEX60DDU001014423 | AMEX60DDU001014423 |
| AMEX60DDU001032257 | LOC115578480[nr]\|ZMYM1[hs] |
| AMEX60DD019267 | NEGR1 |
| AMEX60DDU001042201 | AMEX60DDU001042201 |
| AMEX60DD019639 | AMEX60DD019639 |
| AMEX60DDU001002718 | DPX16_12726[nr] |
| AMEX60DDU001007232 | LOC112543511[nr] |
| AMEX60DD048800 | POU4F1 |
| AMEX60DDU001034792 | AMEX60DDU001034792 |
| AMEX60DD001701 | LOC115478989[nr]\|BDH1[hs] |
| AMEX60DD033838 | CCNC[nr] |
| AMEX60DD024614 | AMEX60DD024614 |
| AMEX60DD023025 | AMEX60DD023025 |
| AMEX60DD020817 | SYNGR3 |
| AMEX60DDU001017445 | AMEX60DDU001017445 |
| AMEX60DD056745 | ROHU_035825[nr]\|PEG10[hs] |
| AMEX60DD055545 | ITPRID2 |
| AMEX60DD010228 | LOC101732366[nr]\|GPR39[hs] |
| AMEX60DDU001014171 | LOC115815316[nr] |
| AMEX60DD030692 | AMEX60DD030692 |
| AMEX60DDU001039799 | ARPP21 |
| AMEX60DD014696 | NDUFA7 |
| AMEX60DDU001024456 | BBIP1[nr] |
| AMEX60DD009462 | PHYPO_G00090970[nr]\|H2BC4[hs] |
| AMEX60DD026603 | AMEX60DD026603 |
| AMEX60DD007893 | LOC115098963[nr]\|MAPK8IP2[hs] |
| AMEX60DD034037 | CD164 |
| AMEX60DD047061 | LOC106530712[nr] |
| AMEX60DDU001004967 | AMEX60DDU001004967 |
| AMEX60DDU001014225 | AMEX60DDU001014225 |
| AMEX60DDU001022209 | AMEX60DDU001022209 |
| AMEX60DD007166 | LPXN |
| AMEX60DD054135 | ZNHIT3 |
| AMEX60DD052720 | GLRX3[nr] |
| AMEX60DDU001010810 | AB205_0137030[nr]\|KYAT3[hs] |
| AMEX60DDU001028646 | AMEX60DDU001028646 |
| AMEX60DDU001021764 | AMEX60DDU001021764 |

| | |
|---|---|
| AMEX60DDU001015145 | AMEX60DDU001015145 |
| AMEX60DDU001016695 | LOC115408980[nr] |
| AMEX60DD048781 | AMEX60DD048781 |
| AMEX60DDU001000118 | LOC106705746[nr]\|LOC105373926[hs] |
| AMEX60DD041104 | AMEX60DD041104 |
| AMEX60DD033023 | AMEX60DD033023 |
| AMEX60DD005635 | ZDHHC18 |
| AMEX60DD043852 | TOMM5 |
| AMEX60DD013554 | STK11 |
| AMEX60DD012329 | LOC114789635[nr]\|ZNF484[hs] |
| AMEX60DDU001000282 | AMEX60DDU001000282 |
| AMEX60DD028542 | RBM39 |
| AMEX60DDU001018135 | AMEX60DDU001018135 |
| AMEX60DDU001022975 | AMEX60DDU001022975 |
| AMEX60DD054473 | AMEX60DD054473 |
| AMEX60DD051134 | DR999_PMT02900[nr]\|UBIAD1[hs] |
| AMEX60DD006418 | STK38L |
| AMEX60DD003841 | CSNK1G1 |
| AMEX60DD038930 | AMEX60DD038930 |
| AMEX60DD004889 | LOC104256371[nr]\|QSER1[hs] |
| AMEX60DD029693 | LOC115465867[nr]\|RDH16[hs] |
| AMEX60DDU001014935 | LOC115472519[nr] |
| AMEX60DD035319 | AMEX60DD035319 |
| AMEX60DD039131 | LOC102461666[nr] |
| AMEX60DDU001032022 | AMEX60DDU001032022 |
| AMEX60DDU001038041 | AMEX60DDU001038041 |
| AMEX60DD031501 | CENPX[nr] |
| AMEX60DDU001015760 | LOC115777477[nr]\|ENV[hs] |
| AMEX60DDU001019933 | AMEX60DDU001019933 |
| AMEX60DDU001030453 | UY3_00202[nr] |
| AMEX60DD048300 | AMEX60DD048300 |
| AMEX60DD012965 | DLG4 |
| AMEX60DD042416 | ANKRA2 |
| AMEX60DD025578 | ATP2B3.L[nr]\|ATP2B3[hs] |
| AMEX60DD020991 | SYN1 |
| AMEX60DDU001021780 | LOC112543511[nr] |
| AMEX60DDU001028860 | LOC108703992[nr]\|NYNRIN[hs] |
| AMEX60DDU001016553 | AMEX60DDU001016553 |
| AMEX60DD027590 | NCOA3 |
| AMEX60DD031562 | AMEX60DD031562 |
| AMEX60DDU001035340 | UY3_00081[nr] |
| AMEX60DDU001024624 | AMEX60DDU001024624 |
| AMEX60DD043874 | CDS1 |
| AMEX60DDU001022129 | AMEX60DDU001022129 |
| AMEX60DD023890 | SUCLG2 |

| | |
| --- | --- |
| AMEX60DDU001014568 | AMEX60DDU001014568 |
| AMEX60DDU001017709 | AMEX60DDU001017709 |
| AMEX60DDU001013082 | LOC109045189[nr] |
| AMEX60DD013954 | BORCS8 |
| AMEX60DD015818 | LOC115094268[nr]\|ZNF300[hs] |
| AMEX60DDU001040597 | AMEX60DDU001040597 |
| AMEX60DD041515 | PIGO |
| AMEX60DDU001037554 | AMEX60DDU001037554 |
| AMEX60DDU001017645 | AMEX60DDU001017645 |
| AMEX60DDU001002431 | LOC107378481[nr] |
| AMEX60DD028626 | AMEX60DD028626 |
| AMEX60DD053405 | ZRANB1 |
| AMEX60DDU001025904 | AMEX60DDU001025904 |
| AMEX60DDU001024776 | AMEX60DDU001024776 |
| AMEX60DD053672 | LOC115074297[nr]\|INMT[hs] |
| AMEX60DD007249 | TMEM109 |
| AMEX60DDU001030350 | AMEX60DDU001030350 |
| AMEX60DDU001003088 | AMEX60DDU001003088 |
| AMEX60DD004102 | AMEX60DD004102 |
| AMEX60DDU001023639 | AMEX60DDU001023639 |
| AMEX60DDU001011655 | AMEX60DDU001011655 |
| AMEX60DD055445 | RAMP1 |
| AMEX60DD011105 | RCOR1 |
| AMEX60DDU001022925 | AMEX60DDU001022925 |
| AMEX60DDU001010259 | AMEX60DDU001010259 |
| AMEX60DDU001013708 | AMEX60DDU001013708 |
| AMEX60DD044862 | AMEX60DD044862 |
| AMEX60DD007928 | LOC102946652[nr]\|SCO2[hs] |
| AMEX60DD003481 | AMEX60DD003481 |
| AMEX60DD053034 | LOC112116122[nr] |
| AMEX60DD047408 | LOC101933128[nr] |
| AMEX60DD056420 | AMEX60DD056420 |
| AMEX60DD047327 | AMEX60DD047327 |
| AMEX60DD007640 | AMEX60DD007640 |
| AMEX60DD018197 | LOC115099856[nr]\|FMO2[hs] |
| AMEX60DDU001000411 | AMEX60DDU001000411 |
| AMEX60DDU001031051 | LOC106733090[nr] |
| AMEX60DDU001027882 | AMEX60DDU001027882 |
| AMEX60DD039537 | LOC111772992[nr] |
| AMEX60DD012327 | AMEX60DD012327 |
| AMEX60DDU001015139 | AMEX60DDU001015139 |
| AMEX60DDU001019164 | LOC112546943[nr] |
| AMEX60DD050306 | TBC1D13 |
| AMEX60DDU001007475 | AMEX60DDU001007475 |
| AMEX60DD043292 | AMEX60DD043292 |

| | |
|---|---|
| AMEX60DDU001023484 | AMEX60DDU001023484 |
| AMEX60DDU001024297 | LOC112545447[nr] |
| AMEX60DDU001019706 | AMEX60DDU001019706 |
| AMEX60DD032391 | AMEX60DD032391 |
| AMEX60DD047273 | ITSN1 |
| AMEX60DDU001003618 | ADIPOR2[hs] |
| AMEX60DDU001039018 | AMEX60DDU001039018 |
| AMEX60DD039836 | AMEX60DD039836 |
| AMEX60DD041631 | AMEX60DD041631 |
| AMEX60DD024128 | LOC108802832[nr]\|MAPKAPK3[hs] |
| AMEX60DDU001028822 | AMEX60DDU001028822 |
| AMEX60DD029892 | LOC112543511[nr] |
| AMEX60DD018859 | DNASE2B[nr] |
| AMEX60DDU001034982 | LOC112545447[nr] |
| AMEX60DDU001020420 | D9C73_028124[nr] |
| AMEX60DDU001036805 | DPX16_12726[nr] |
| AMEX60DD040776 | AMEX60DD040776 |
| AMEX60DDU001007736 | AMEX60DDU001007736 |
| AMEX60DD001342 | AMEX60DD001342 |
| AMEX60DDU001007743 | AMEX60DDU001007743 |
| AMEX60DD042853 | AMEX60DD042853 |
| AMEX60DD037499 | LOC104150575[nr]\|HS6ST2[hs] |
| AMEX60DDU001009911 | LOC112545658[nr] |
| AMEX60DDU001026446 | LOC112547415[nr] |
| AMEX60DDU001034198 | AMEX60DDU001034198 |
| AMEX60DDU001017610 | UY3_15155[nr] |
| AMEX60DDU001013481 | LOC107378481[nr] |
| AMEX60DD029727 | NAB2 |
| AMEX60DDU001037898 | AMEX60DDU001037898 |
| AMEX60DDU001039085 | AMEX60DDU001039085 |
| AMEX60DD011346 | ASZ78_001595[nr]\|ANAPC13[hs] |
| AMEX60DD015499 | CSNK2A2[nr] |
| AMEX60DD031247 | AMEX60DD031247 |
| AMEX60DDU001041007 | AMEX60DDU001041007 |
| AMEX60DD022752 | ZNF385D |
| AMEX60DDU001038634 | AMEX60DDU001038634 |
| AMEX60DDU001003889 | ROHU_006667[nr] |
| AMEX60DDU001030674 | AMEX60DDU001030674 |
| AMEX60DD021449 | DEXI |
| AMEX60DDU001029970 | AMEX60DDU001029970 |
| AMEX60DDU001010137 | RAB30 |
| AMEX60DD009524 | E1301_TTI013651[nr] |
| AMEX60DDU001024399 | LOC106702273[nr] |
| AMEX60DD007374 | SELENOH |
| AMEX60DDU001017182 | LOC115080906[nr] |

| | |
|---|---|
| AMEX60DD047824 | LYG2.S[nr]\|LYG2[hs] |
| AMEX60DD039525 | IMPACT |
| AMEX60DD020405 | IFT140 |
| AMEX60DD008264 | AMEX60DD008264 |
| AMEX60DD023955 | ATRIP |
| AMEX60DD036859 | ZFP993[nr]\|ZNF850[hs] |
| AMEX60DDU001000472 | AMEX60DDU001000472 |
| AMEX60DDU001017474 | AMEX60DDU001017474 |
| AMEX60DDU001039602 | AMEX60DDU001039602 |
| AMEX60DDU001007458 | AMEX60DDU001007458 |
| AMEX60DDU001012128 | AMEX60DDU001012128 |
| AMEX60DD007872 | GOLGB1 |
| AMEX60DDU001029423 | AMEX60DDU001029423 |
| AMEX60DDU001037182 | AMEX60DDU001037182 |
| AMEX60DD007825 | ELK3 |
| AMEX60DDU001039046 | AMEX60DDU001039046 |
| AMEX60DDU001037976 | AMEX60DDU001037976 |
| AMEX60DDU001018603 | AMEX60DDU001018603 |
| AMEX60DD013669 | AMEX60DD013669 |
| AMEX60DDU001023436 | AMEX60DDU001023436 |
| AMEX60DDU001018469 | AMEX60DDU001018469 |
| AMEX60DD040598 | EOD39_14446[nr] |
| AMEX60DD035389 | PAPOLG |
| AMEX60DD022148 | CROT[nr] |
| AMEX60DD038970 | TMEM245 |
| AMEX60DDU001027348 | AMEX60DDU001027348 |
| AMEX60DDU001015570 | LOC112547415[nr] |
| AMEX60DDU001025565 | AMEX60DDU001025565 |
| AMEX60DD042472 | FAM151B |
| AMEX60DDU001005857 | AMEX60DDU001005857 |
| AMEX60DD055538 | COL6A2 |
| AMEX60DDU001026208 | AMEX60DDU001026208 |
| AMEX60DDU001010963 | AMEX60DDU001010963 |
| AMEX60DD039338 | AMEX60DD039338 |
| AMEX60DDU001029206 | AMEX60DDU001029206 |
| AMEX60DD041204 | LOC108803380[nr]\|ZNF84[hs] |
| AMEX60DDU001029573 | AMEX60DDU001029573 |
| AMEX60DDU001020368 | AMEX60DDU001020368 |
| AMEX60DDU001007734 | LOC115777205[nr] |
| AMEX60DDU001003971 | LOC112545658[nr] |
| AMEX60DD008038 | TMEM209 |
| AMEX60DDU001034163 | AMEX60DDU001034163 |
| AMEX60DDU001009175 | LOC107575093[nr] |
| AMEX60DDU001005149 | AMEX60DDU001005149 |
| AMEX60DD000068 | AMEX60DD000068 |

| | |
|---|---|
| AMEX60DDU001011497 | AMEX60DDU001011497 |
| AMEX60DDU001024586 | LOC108698892[nr]\|NYNRIN[hs] |
| AMEX60DDU001037454 | AMEX60DDU001037454 |
| AMEX60DDU001037874 | AMEX60DDU001037874 |
| AMEX60DDU001020026 | AMEX60DDU001020026 |
| AMEX60DD045679 | KLF3 |
| AMEX60DD008062 | EXOC4 |
| AMEX60DDU001010686 | LOC115395558[nr] |
| AMEX60DD043517 | AMEX60DD043517 |
| AMEX60DD005647 | AMEX60DD005647 |
| AMEX60DDU001003387 | AMEX60DDU001003387 |
| AMEX60DDU001018887 | AMEX60DDU001018887 |
| AMEX60DDU001003463 | LOC102079249[nr]\|NAG13[hs] |
| AMEX60DDU001026775 | AMEX60DDU001026775 |
| AMEX60DDU001031488 | AMEX60DDU001031488 |
| AMEX60DDU001010442 | LOC115084588[nr] |
| AMEX60DDU001027229 | AMEX60DDU001027229 |
| AMEX60DDU001016242 | AMEX60DDU001016242 |
| AMEX60DDU001018788 | PARPI_0008722[nr] |
| AMEX60DDU001035081 | AMEX60DDU001035081 |
| AMEX60DDU001027191 | AMEX60DDU001027191 |
| AMEX60DD004748 | RIC3 |
| AMEX60DDU001031407 | AMEX60DDU001031407 |
| AMEX60DD022772 | DR999_PMT04819[nr]\|RAB5A[hs] |
| AMEX60DDU001018615 | LOC112543511[nr] |
| AMEX60DDU001040221 | AMEX60DDU001040221 |
| AMEX60DD035147 | AMEX60DD035147 |
| AMEX60DDU001008762 | AMEX60DDU001008762 |
| AMEX60DD020854 | AMEX60DD020854 |
| AMEX60DD000194 | AMEX60DD000194 |
| AMEX60DD000352 | LOC115661064[nr] |
| AMEX60DD000879 | AMEX60DD000879 |
| AMEX60DD001528 | AMEX60DD001528 |
| AMEX60DD001594 | AMEX60DD001594 |
| AMEX60DD001644 | AMEX60DD001644 |
| AMEX60DD001896 | AMEX60DD001896 |
| AMEX60DD002115 | LOC115082697[nr] |
| AMEX60DD002220 | AMEX60DD002220 |
| AMEX60DD002242 | AB205_0138780[nr]\|HDLBP[hs] |
| AMEX60DD002337 | BANF1.S[nr]\|BANF1[hs] |
| AMEX60DD002587 | AMEX60DD002587 |
| AMEX60DD002657 | ADIPOQ |
| AMEX60DD002664 | AMEX60DD002664 |
| AMEX60DD003165 | AMEX60DD003165 |
| AMEX60DD003502 | AMEX60DD003502 |

| | |
|---|---|
| AMEX60DD003700 | AMEX60DD003700 |
| AMEX60DD003729 | AMEX60DD003729 |
| AMEX60DD003735 | AMEX60DD003735 |
| AMEX60DD004071 | XELAEV_18029838MG[nr] |
| AMEX60DD004132 | AMEX60DD004132 |
| AMEX60DD004380 | LOC111606693[nr] |
| AMEX60DD004742 | AMEX60DD004742 |
| AMEX60DD004890 | LOC108705424[nr] |
| AMEX60DD004899 | AMEX60DD004899 |
| AMEX60DD005008 | AMEX60DD005008 |
| AMEX60DD005237 | AMEX60DD005237 |
| AMEX60DD005421 | AMEX60DD005421 |
| AMEX60DD005481 | AMEX60DD005481 |
| AMEX60DD005571 | AMEX60DD005571 |
| AMEX60DD005735 | LOC108708109[nr]\|UMOD[hs] |
| AMEX60DD006258 | GPR37 |
| AMEX60DD006642 | AMEX60DD006642 |
| AMEX60DD006970 | AMEX60DD006970 |
| AMEX60DD006972 | AMEX60DD006972 |
| AMEX60DD007045 | LOC106593825[nr] |
| AMEX60DD007293 | AMEX60DD007293 |
| AMEX60DD007578 | AMEX60DD007578 |
| AMEX60DD007624 | AMEX60DD007624 |
| AMEX60DD007759 | AMEX60DD007759 |
| AMEX60DD007969 | AMEX60DD007969 |
| AMEX60DD007999 | AMEX60DD007999 |
| AMEX60DD008271 | LOC102361187[nr] |
| AMEX60DD008328 | AMEX60DD008328 |
| AMEX60DD008421 | PAH |
| AMEX60DD008818 | AMEX60DD008818 |
| AMEX60DD008980 | ITGB3BP[nr] |
| AMEX60DD009115 | AMEX60DD009115 |
| AMEX60DD009364 | VH2.29M[nr] |
| AMEX60DD009400 | N/A |
| AMEX60DD009405 | VH10.33Y[nr] |
| AMEX60DD009760 | AMEX60DD009760 |
| AMEX60DD010080 | AMEX60DD010080 |
| AMEX60DD010136 | LOC113746826[nr] |
| AMEX60DD010451 | AMEX60DD010451 |
| AMEX60DD010747 | AMEX60DD010747 |
| AMEX60DD010900 | AMEX60DD010900 |
| AMEX60DD010927 | AMEX60DD010927 |
| AMEX60DD010942 | AMEX60DD010942 |
| AMEX60DD010964 | AMEX60DD010964 |
| AMEX60DD011027 | AMEX60DD011027 |

| | |
|---|---|
| AMEX60DD011294 | OJAV_G00236990[nr] |
| AMEX60DD011410 | ATG2B |
| AMEX60DD011525 | AMEX60DD011525 |
| AMEX60DD011674 | AMEX60DD011674 |
| AMEX60DD011721 | AMEX60DD011721 |
| AMEX60DD012231 | AMEX60DD012231 |
| AMEX60DD012380 | AMEX60DD012380 |
| AMEX60DD012675 | AMEX60DD012675 |
| AMEX60DD012787 | AMEX60DD012787 |
| AMEX60DD012909 | AMEX60DD012909 |
| AMEX60DD012952 | AMEX60DD012952 |
| AMEX60DD013077 | ROHU_007131[nr] |
| AMEX60DD013106 | AMEX60DD013106 |
| AMEX60DD013213 | AMEX60DD013213 |
| AMEX60DD013562 | DPX16_23575[nr] |
| AMEX60DD013591 | AMEX60DD013591 |
| AMEX60DD013683 | DPX16_23575[nr] |
| AMEX60DD013685 | AMEX60DD013685 |
| AMEX60DD013940 | AMEX60DD013940 |
| AMEX60DD014235 | AMEX60DD014235 |
| AMEX60DD014259 | AMEX60DD014259 |
| AMEX60DD014273 | DPX16_23575[nr] |
| AMEX60DD014332 | AMEX60DD014332 |
| AMEX60DD014373 | AMEX60DD014373 |
| AMEX60DD014375 | AMEX60DD014375 |
| AMEX60DD014438 | AMEX60DD014438 |
| AMEX60DD014465 | LOC102461666[nr] |
| AMEX60DD014594 | AMEX60DD014594 |
| AMEX60DD014695 | AMEX60DD014695 |
| AMEX60DD014997 | AMEX60DD014997 |
| AMEX60DD015216 | AMEX60DD015216 |
| AMEX60DD015236 | AMEX60DD015236 |
| AMEX60DD015274 | AMEX60DD015274 |
| AMEX60DD015317 | AMEX60DD015317 |
| AMEX60DD015323 | AMEX60DD015323 |
| AMEX60DD015634 | ITGB3BP[nr] |
| AMEX60DD015775 | AMEX60DD015775 |
| AMEX60DD016266 | AMEX60DD016266 |
| AMEX60DD016298 | AMEX60DD016298 |
| AMEX60DD016460 | AMEX60DD016460 |
| AMEX60DD016463 | AMEX60DD016463 |
| AMEX60DD016531 | AMEX60DD016531 |
| AMEX60DD016532 | AMEX60DD016532 |
| AMEX60DD016880 | OJAV_G00236990[nr] |
| AMEX60DD016930 | AMEX60DD016930 |

| | |
|---|---|
| AMEX60DD017018 | AMEX60DD017018 |
| AMEX60DD017025 | AMEX60DD017025 |
| AMEX60DD017195 | AMEX60DD017195 |
| AMEX60DD017463 | AMEX60DD017463 |
| AMEX60DD017617 | AMEX60DD017617 |
| AMEX60DD017693 | AMEX60DD017693 |
| AMEX60DD017793 | AMEX60DD017793 |
| AMEX60DD017829 | AMEX60DD017829 |
| AMEX60DD017845 | BBS2 |
| AMEX60DD018178 | AMEX60DD018178 |
| AMEX60DD018238 | ROHU_028348[nr]\|LC27[hs] |
| AMEX60DD018298 | LOC100336538[nr] |
| AMEX60DD018300 | CHK1[nr] |
| AMEX60DD018474 | AMEX60DD018474 |
| AMEX60DD018688 | AMEX60DD018688 |
| AMEX60DD018822 | AMEX60DD018822 |
| AMEX60DD018886 | AMEX60DD018886 |
| AMEX60DD019018 | AMEX60DD019018 |
| AMEX60DD019053 | AMEX60DD019053 |
| AMEX60DD019099 | AMEX60DD019099 |
| AMEX60DD019245 | AMEX60DD019245 |
| AMEX60DD019306 | IP6K3[nr] |
| AMEX60DD019330 | ME1[nr]\|ME3[hs] |
| AMEX60DD019436 | AMEX60DD019436 |
| AMEX60DD019662 | AMEX60DD019662 |
| AMEX60DD019824 | AMEX60DD019824 |
| AMEX60DD019904 | AMEX60DD019904 |
| AMEX60DD020006 | AMEX60DD020006 |
| AMEX60DD020541 | AMEX60DD020541 |
| AMEX60DD020768 | AMEX60DD020768 |
| AMEX60DD021093 | LOC111671084[nr]\|MYH7[hs] |
| AMEX60DD021109 | LOC115096381[nr] |
| AMEX60DD021110 | LOC115096376[nr]\|MYH8[hs] |
| AMEX60DD021163 | AMEX60DD021163 |
| AMEX60DD021488 | AMEX60DD021488 |
| AMEX60DD021510 | AMEX60DD021510 |
| AMEX60DD021563 | AMEX60DD021563 |
| AMEX60DD021625 | AMEX60DD021625 |
| AMEX60DD021846 | LOC114595149[nr] |
| AMEX60DD022187 | AMEX60DD022187 |
| AMEX60DD022197 | AMEX60DD022197 |
| AMEX60DD022214 | LOC112543511[nr] |
| AMEX60DD022250 | AMEX60DD022250 |
| AMEX60DD022627 | AMEX60DD022627 |
| AMEX60DD022628 | AMEX60DD022628 |

| | |
|---|---|
| AMEX60DD022664 | LOC112111638[nr]\|NEK10[hs] |
| AMEX60DD022669 | AMEX60DD022669 |
| AMEX60DD022745 | AMEX60DD022745 |
| AMEX60DD022749 | AMEX60DD022749 |
| AMEX60DD022873 | AMEX60DD022873 |
| AMEX60DD023263 | AMEX60DD023263 |
| AMEX60DD023271 | D9C73_028471[nr]\|LOC100289269[hs] |
| AMEX60DD023279 | AMEX60DD023279 |
| AMEX60DD023292 | AMEX60DD023292 |
| AMEX60DD023452 | AMEX60DD023452 |
| AMEX60DD023691 | AMEX60DD023691 |
| AMEX60DD023924 | AMEX60DD023924 |
| AMEX60DD023931 | AMEX60DD023931 |
| AMEX60DD023940 | AMEX60DD023940 |
| AMEX60DD023975 | AMEX60DD023975 |
| AMEX60DD024246 | AMEX60DD024246 |
| AMEX60DD024377 | LOC115479400[nr]\|ADAD1[hs] |
| AMEX60DD024586 | AMEX60DD024586 |
| AMEX60DD024733 | AMEX60DD024733 |
| AMEX60DD024851 | CKM |
| AMEX60DD025237 | AMEX60DD025237 |
| AMEX60DD025249 | AMEX60DD025249 |
| AMEX60DD025849 | OTOA |
| AMEX60DD025876 | AMEX60DD025876 |
| AMEX60DD026073 | AMEX60DD026073 |
| AMEX60DD026195 | ND5 |
| AMEX60DD026279 | LOC113746826[nr] |
| AMEX60DD026496 | AMEX60DD026496 |
| AMEX60DD026626 | AMEX60DD026626 |
| AMEX60DD026894 | AMEX60DD026894 |
| AMEX60DD027030 | AMEX60DD027030 |
| AMEX60DD027136 | AMEX60DD027136 |
| AMEX60DD027490 | AMEX60DD027490 |
| AMEX60DD027500 | AMEX60DD027500 |
| AMEX60DD027582 | AMEX60DD027582 |
| AMEX60DD027606 | AMEX60DD027606 |
| AMEX60DD027672 | AMEX60DD027672 |
| AMEX60DD027715 | LOC113837993[nr] |
| AMEX60DD027987 | AMEX60DD027987 |
| AMEX60DD028222 | AMEX60DD028222 |
| AMEX60DD028466 | AMEX60DD028466 |
| AMEX60DD028550 | AMEX60DD028550 |
| AMEX60DD028785 | AMEX60DD028785 |
| AMEX60DD028913 | AMEX60DD028913 |
| AMEX60DD028923 | AMEX60DD028923 |

| | |
|---|---|
| AMEX60DD029032 | LRFN4B[nr]\|HCG_1642748[hs] |
| AMEX60DD029120 | AMEX60DD029120 |
| AMEX60DD029134 | D9C73_027967[nr] |
| AMEX60DD029676 | AMEX60DD029676 |
| AMEX60DD029702 | D9C73_028124[nr] |
| AMEX60DD029730 | AMEX60DD029730 |
| AMEX60DD029888 | AMEX60DD029888 |
| AMEX60DD030067 | OJAV_G00236990[nr] |
| AMEX60DD030229 | RPL14 |
| AMEX60DD030237 | LOC107982772[nr]\|PCDHGA3[hs] |
| AMEX60DD030549 | MYHC[nr]\|MYH6[hs] |
| AMEX60DD030559 | AMEX60DD030559 |
| AMEX60DD030717 | AMEX60DD030717 |
| AMEX60DD030753 | AMEX60DD030753 |
| AMEX60DD031024 | AMEX60DD031024 |
| AMEX60DD031253 | AMEX60DD031253 |
| AMEX60DD031591 | AMEX60DD031591 |
| AMEX60DD032353 | AMEX60DD032353 |
| AMEX60DD032469 | AMEX60DD032469 |
| AMEX60DD032763 | N/A |
| AMEX60DD032994 | AMEX60DD032994 |
| AMEX60DD033008 | LOC100336538[nr] |
| AMEX60DD033118 | AMEX60DD033118 |
| AMEX60DD033174 | AMEX60DD033174 |
| AMEX60DD033195 | AMEX60DD033195 |
| AMEX60DD033248 | ROHU_030003[nr]\|NYNRIN[hs] |
| AMEX60DD033251 | AMEX60DD033251 |
| AMEX60DD033270 | AMEX60DD033270 |
| AMEX60DD033379 | AMEX60DD033379 |
| AMEX60DD033465 | AMEX60DD033465 |
| AMEX60DD033466 | AMEX60DD033466 |
| AMEX60DD033622 | AMEX60DD033622 |
| AMEX60DD033747 | AMEX60DD033747 |
| AMEX60DD033904 | AMEX60DD033904 |
| AMEX60DD033932 | AMEX60DD033932 |
| AMEX60DD034042 | AMEX60DD034042 |
| AMEX60DD034075 | AMEX60DD034075 |
| AMEX60DD034144 | AMEX60DD034144 |
| AMEX60DD034419 | AMEX60DD034419 |
| AMEX60DD034461 | AMEX60DD034461 |
| AMEX60DD034812 | AMEX60DD034812 |
| AMEX60DD034815 | AMEX60DD034815 |
| AMEX60DD034917 | AMEX60DD034917 |
| AMEX60DD035260 | LOC112432775[nr] |
| AMEX60DD035272 | HNRNPM[nr] |

| | |
|---|---|
| AMEX60DD035320 | LOC115094346[nr]\|ZNF282[hs] |
| AMEX60DD035639 | AMEX60DD035639 |
| AMEX60DD035854 | AMEX60DD035854 |
| AMEX60DD036127 | RWDD1[nr] |
| AMEX60DD036357 | AMEX60DD036357 |
| AMEX60DD036696 | AMEX60DD036696 |
| AMEX60DD036726 | AMEX60DD036726 |
| AMEX60DD036736 | AMEX60DD036736 |
| AMEX60DD036761 | AMEX60DD036761 |
| AMEX60DD036989 | AMEX60DD036989 |
| AMEX60DD037039 | AMEX60DD037039 |
| AMEX60DD037161 | LOC115169686[nr] |
| AMEX60DD037471 | AMEX60DD037471 |
| AMEX60DD037577 | AMEX60DD037577 |
| AMEX60DD037625 | AMEX60DD037625 |
| AMEX60DD037728 | ROHU_016906[nr] |
| AMEX60DD037891 | AMEX60DD037891 |
| AMEX60DD037967 | ROHU_016906[nr] |
| AMEX60DD038097 | AMEX60DD038097 |
| AMEX60DD038125 | OJAV_G00236990[nr] |
| AMEX60DD038147 | AMEX60DD038147 |
| AMEX60DD038367 | AMEX60DD038367 |
| AMEX60DD038482 | AMEX60DD038482 |
| AMEX60DD038964 | AMEX60DD038964 |
| AMEX60DD038975 | AMEX60DD038975 |
| AMEX60DD039053 | AMEX60DD039053 |
| AMEX60DD039324 | AMEX60DD039324 |
| AMEX60DD039361 | AMEX60DD039361 |
| AMEX60DD039454 | AMEX60DD039454 |
| AMEX60DD039555 | LOC113837993[nr] |
| AMEX60DD039981 | AMEX60DD039981 |
| AMEX60DD040212 | LOC114455105[nr] |
| AMEX60DD040378 | AMEX60DD040378 |
| AMEX60DD040484 | AMEX60DD040484 |
| AMEX60DD040897 | AMEX60DD040897 |
| AMEX60DD041092 | AMEX60DD041092 |
| AMEX60DD041311 | AMEX60DD041311 |
| AMEX60DD041411 | AMEX60DD041411 |
| AMEX60DD041495 | AMEX60DD041495 |
| AMEX60DD041615 | AMEX60DD041615 |
| AMEX60DD041616 | AMEX60DD041616 |
| AMEX60DD041640 | AMEX60DD041640 |
| AMEX60DD041953 | ROHU_007131[nr] |
| AMEX60DD041972 | C7 |
| AMEX60DD042171 | ROHU_007131[nr] |

| | |
| --- | --- |
| AMEX60DD042203 | AMEX60DD042203 |
| AMEX60DD042287 | AMEX60DD042287 |
| AMEX60DD042297 | TSP-4[nr]\|THBS4[hs] |
| AMEX60DD042470 | AMEX60DD042470 |
| AMEX60DD042647 | OJAV_G00236990[nr] |
| AMEX60DD043120 | AMEX60DD043120 |
| AMEX60DD043159 | AMEX60DD043159 |
| AMEX60DD043172 | AMEX60DD043172 |
| AMEX60DD043301 | AMEX60DD043301 |
| AMEX60DD043325 | AMEX60DD043325 |
| AMEX60DD044017 | AMEX60DD044017 |
| AMEX60DD044121 | AMEX60DD044121 |
| AMEX60DD044516 | LOC113837993[nr] |
| AMEX60DD044519 | AMEX60DD044519 |
| AMEX60DD044749 | NS[nr] |
| AMEX60DD045064 | OJAV_G00236990[nr] |
| AMEX60DD045250 | AMEX60DD045250 |
| AMEX60DD045284 | LOC100336538[nr] |
| AMEX60DD045349 | AMEX60DD045349 |
| AMEX60DD045431 | AMEX60DD045431 |
| AMEX60DD045447 | AMEX60DD045447 |
| AMEX60DD045475 | AMEX60DD045475 |
| AMEX60DD045757 | LC27[hs] |
| AMEX60DD045803 | L1TD1-LIKE[nr] |
| AMEX60DD045804 | WDR3[nr]\|LOC100130764[hs] |
| AMEX60DD045842 | AMEX60DD045842 |
| AMEX60DD045936 | LYPLA2 |
| AMEX60DD045992 | AMEX60DD045992 |
| AMEX60DD046104 | AMEX60DD046104 |
| AMEX60DD046223 | AMEX60DD046223 |
| AMEX60DD046759 | LOC111559105[nr]\|ZNF674[hs] |
| AMEX60DD046862 | OCM4.4.L[nr]\|PVALB[hs] |
| AMEX60DD047011 | AMEX60DD047011 |
| AMEX60DD047143 | CHK1[nr] |
| AMEX60DD047435 | AMEX60DD047435 |
| AMEX60DD047536 | AMEX60DD047536 |
| AMEX60DD047730 | LOC114112675[nr] |
| AMEX60DD047957 | HNRNPL[nr] |
| AMEX60DD048382 | AMEX60DD048382 |
| AMEX60DD048525 | AMEX60DD048525 |
| AMEX60DD048596 | LOC106887325[nr]\|MKLN1[hs] |
| AMEX60DD048708 | AMEX60DD048708 |
| AMEX60DD048709 | AMEX60DD048709 |
| AMEX60DD048814 | AMEX60DD048814 |
| AMEX60DD048839 | LOC108698892[nr] |

| | |
| --- | --- |
| AMEX60DD049116 | AMEX60DD049116 |
| AMEX60DD049455 | CWF19L2 |
| AMEX60DD049661 | ROHU_001489[nr]\|NYNRIN[hs] |
| AMEX60DD049740 | LOC111606693[nr] |
| AMEX60DD050083 | AMEX60DD050083 |
| AMEX60DD050123 | LOC110543936[nr]\|ZNF624[hs] |
| AMEX60DD050141 | AMEX60DD050141 |
| AMEX60DD051069 | LOC115098072[nr]\|CDK5RAP2[hs] |
| AMEX60DD051096 | AMEX60DD051096 |
| AMEX60DD051196 | VMD2[nr] |
| AMEX60DD051813 | AMEX60DD051813 |
| AMEX60DD051975 | AMEX60DD051975 |
| AMEX60DD052036 | AMEX60DD052036 |
| AMEX60DD052041 | AMEX60DD052041 |
| AMEX60DD052164 | AMEX60DD052164 |
| AMEX60DD052327 | LOC111772992[nr] |
| AMEX60DD052798 | AMEX60DD052798 |
| AMEX60DD052801 | AMEX60DD052801 |
| AMEX60DD052973 | TIMELESS |
| AMEX60DD053234 | AMEX60DD053234 |
| AMEX60DD053424 | AMEX60DD053424 |
| AMEX60DD053487 | AMEX60DD053487 |
| AMEX60DD053880 | AMEX60DD053880 |
| AMEX60DD054008 | LOC107078102[nr] |
| AMEX60DD054193 | AMEX60DD054193 |
| AMEX60DD054493 | AMEX60DD054493 |
| AMEX60DD054567 | LOC115936873[nr]\|PITPNM3[hs] |
| AMEX60DD054604 | USP32.S[nr]\|USP6[hs] |
| AMEX60DD054620 | AMEX60DD054620 |
| AMEX60DD054633 | BRIP1[hs] |
| AMEX60DD054780 | AMEX60DD054780 |
| AMEX60DD054962 | C6H9ORF64[nr]\|C9ORF64[hs] |
| AMEX60DD056020 | AMEX60DD056020 |
| AMEX60DD056119 | AMEX60DD056119 |
| AMEX60DD056175 | AMEX60DD056175 |
| AMEX60DD056423 | AMEX60DD056423 |
| AMEX60DD056543 | LOC102569515[nr]\|ZNF525[hs] |
| AMEX60DD056594 | AMEX60DD056594 |
| AMEX60DD056774 | AMEX60DD056774 |
| AMEX60DD056798 | AMEX60DD056798 |
| AMEX60DDU001000008 | AMEX60DDU001000008 |
| AMEX60DDU001000044 | AMEX60DDU001000044 |
| AMEX60DDU001000090 | AMEX60DDU001000090 |
| AMEX60DDU001000124 | LOC115086022[nr] |
| AMEX60DDU001000159 | AMEX60DDU001000159 |

| | |
|---|---|
| AMEX60DDU001000350 | AMEX60DDU001000350 |
| AMEX60DDU001000390 | AMEX60DDU001000390 |
| AMEX60DDU001000405 | AMEX60DDU001000405 |
| AMEX60DDU001000421 | AMEX60DDU001000421 |
| AMEX60DDU001000433 | AMEX60DDU001000433 |
| AMEX60DDU001000446 | AMEX60DDU001000446 |
| AMEX60DDU001000623 | LOC106705818[nr]\|GTF2IRD2B[hs] |
| AMEX60DDU001000820 | PARPI_0025344[nr] |
| AMEX60DDU001000891 | TMOD4 |
| AMEX60DDU001000892 | AMEX60DDU001000892 |
| AMEX60DDU001000898 | AMEX60DDU001000898 |
| AMEX60DDU001000937 | AMEX60DDU001000937 |
| AMEX60DDU001000956 | AMEX60DDU001000956 |
| AMEX60DDU001000998 | LOC115458260[nr] |
| AMEX60DDU001001097 | AMEX60DDU001001097 |
| AMEX60DDU001001118 | AMEX60DDU001001118 |
| AMEX60DDU001001143 | AMEX60DDU001001143 |
| AMEX60DDU001001235 | AMEX60DDU001001235 |
| AMEX60DDU001001240 | AMEX60DDU001001240 |
| AMEX60DDU001001257 | AMEX60DDU001001257 |
| AMEX60DDU001001316 | AMEX60DDU001001316 |
| AMEX60DDU001001321 | AMEX60DDU001001321 |
| AMEX60DDU001001353 | AMEX60DDU001001353 |
| AMEX60DDU001001415 | AMEX60DDU001001415 |
| AMEX60DDU001001527 | AMEX60DDU001001527 |
| AMEX60DDU001001641 | AMEX60DDU001001641 |
| AMEX60DDU001001667 | AMEX60DDU001001667 |
| AMEX60DDU001001766 | AMEX60DDU001001766 |
| AMEX60DDU001001779 | AMEX60DDU001001779 |
| AMEX60DDU001001784 | AMEX60DDU001001784 |
| AMEX60DDU001001793 | AMEX60DDU001001793 |
| AMEX60DDU001001831 | AMEX60DDU001001831 |
| AMEX60DDU001002019 | AMEX60DDU001002019 |
| AMEX60DDU001002041 | LOC102444972[nr] |
| AMEX60DDU001002058 | AMEX60DDU001002058 |
| AMEX60DDU001002115 | AMEX60DDU001002115 |
| AMEX60DDU001002219 | AMEX60DDU001002219 |
| AMEX60DDU001002221 | AMEX60DDU001002221 |
| AMEX60DDU001002237 | AMEX60DDU001002237 |
| AMEX60DDU001002264 | AMEX60DDU001002264 |
| AMEX60DDU001002336 | AMEX60DDU001002336 |
| AMEX60DDU001002367 | AMEX60DDU001002367 |
| AMEX60DDU001002378 | AMEX60DDU001002378 |
| AMEX60DDU001002458 | AMEX60DDU001002458 |
| AMEX60DDU001002566 | AMEX60DDU001002566 |

| | |
|---|---|
| AMEX60DDU001002584 | AMEX60DDU001002584 |
| AMEX60DDU001002592 | MMAB[nr] |
| AMEX60DDU001002620 | AMEX60DDU001002620 |
| AMEX60DDU001002811 | AMEX60DDU001002811 |
| AMEX60DDU001002861 | AMEX60DDU001002861 |
| AMEX60DDU001002881 | AMEX60DDU001002881 |
| AMEX60DDU001002894 | AMEX60DDU001002894 |
| AMEX60DDU001002943 | DUI87_09326[nr] |
| AMEX60DDU001002981 | AMEX60DDU001002981 |
| AMEX60DDU001002995 | AMEX60DDU001002995 |
| AMEX60DDU001003089 | AMEX60DDU001003089 |
| AMEX60DDU001003171 | AMEX60DDU001003171 |
| AMEX60DDU001003179 | AMEX60DDU001003179 |
| AMEX60DDU001003184 | AMEX60DDU001003184 |
| AMEX60DDU001003260 | AMEX60DDU001003260 |
| AMEX60DDU001003380 | LOC108696565[nr] |
| AMEX60DDU001003399 | AMEX60DDU001003399 |
| AMEX60DDU001003514 | AMEX60DDU001003514 |
| AMEX60DDU001003520 | AMEX60DDU001003520 |
| AMEX60DDU001003526 | AMEX60DDU001003526 |
| AMEX60DDU001003576 | AMEX60DDU001003576 |
| AMEX60DDU001003586 | LOC110367967[nr] |
| AMEX60DDU001003590 | AMEX60DDU001003590 |
| AMEX60DDU001003639 | AMEX60DDU001003639 |
| AMEX60DDU001003668 | AMEX60DDU001003668 |
| AMEX60DDU001003717 | AMEX60DDU001003717 |
| AMEX60DDU001003723 | NAP1L1.S[nr] |
| AMEX60DDU001003789 | AMEX60DDU001003789 |
| AMEX60DDU001003796 | AMEX60DDU001003796 |
| AMEX60DDU001003797 | AMEX60DDU001003797 |
| AMEX60DDU001003838 | AMEX60DDU001003838 |
| AMEX60DDU001003841 | AMEX60DDU001003841 |
| AMEX60DDU001003884 | AMEX60DDU001003884 |
| AMEX60DDU001004025 | AMEX60DDU001004025 |
| AMEX60DDU001004073 | AMEX60DDU001004073 |
| AMEX60DDU001004093 | AMEX60DDU001004093 |
| AMEX60DDU001004282 | AMEX60DDU001004282 |
| AMEX60DDU001004285 | AMEX60DDU001004285 |
| AMEX60DDU001004448 | AMEX60DDU001004448 |
| AMEX60DDU001004516 | LOC112543511[nr] |
| AMEX60DDU001004526 | AMEX60DDU001004526 |
| AMEX60DDU001004528 | LOC106705246[nr] |
| AMEX60DDU001004550 | AMEX60DDU001004550 |
| AMEX60DDU001004640 | AMEX60DDU001004640 |
| AMEX60DDU001004652 | AMEX60DDU001004652 |

| | |
| --- | --- |
| AMEX60DDU001004673 | AMEX60DDU001004673 |
| AMEX60DDU001004685 | AMEX60DDU001004685 |
| AMEX60DDU001004786 | AMEX60DDU001004786 |
| AMEX60DDU001004843 | ARMT1[nr] |
| AMEX60DDU001004865 | AMEX60DDU001004865 |
| AMEX60DDU001004876 | AMEX60DDU001004876 |
| AMEX60DDU001004902 | AMEX60DDU001004902 |
| AMEX60DDU001004980 | AMEX60DDU001004980 |
| AMEX60DDU001005095 | LOC115472519[nr] |
| AMEX60DDU001005099 | CHSY3[nr]\|ZBED9[hs] |
| AMEX60DDU001005128 | AMEX60DDU001005128 |
| AMEX60DDU001005310 | AMEX60DDU001005310 |
| AMEX60DDU001005314 | AMEX60DDU001005314 |
| AMEX60DDU001005323 | AMEX60DDU001005323 |
| AMEX60DDU001005330 | AMEX60DDU001005330 |
| AMEX60DDU001005347 | AMEX60DDU001005347 |
| AMEX60DDU001005362 | AMEX60DDU001005362 |
| AMEX60DDU001005530 | AMEX60DDU001005530 |
| AMEX60DDU001005534 | AMEX60DDU001005534 |
| AMEX60DDU001005585 | AMEX60DDU001005585 |
| AMEX60DDU001005662 | LOC114645493[nr] |
| AMEX60DDU001005692 | AMEX60DDU001005692 |
| AMEX60DDU001005782 | AMEX60DDU001005782 |
| AMEX60DDU001005816 | AMEX60DDU001005816 |
| AMEX60DDU001005898 | LOC115395558[nr] |
| AMEX60DDU001005917 | AMEX60DDU001005917 |
| AMEX60DDU001005927 | AMEX60DDU001005927 |
| AMEX60DDU001006125 | AMEX60DDU001006125 |
| AMEX60DDU001006129 | AMEX60DDU001006129 |
| AMEX60DDU001006246 | AMEX60DDU001006246 |
| AMEX60DDU001006303 | AMEX60DDU001006303 |
| AMEX60DDU001006401 | E1301_TTI015652[nr] |
| AMEX60DDU001006409 | AMEX60DDU001006409 |
| AMEX60DDU001006437 | AMEX60DDU001006437 |
| AMEX60DDU001006440 | AMEX60DDU001006440 |
| AMEX60DDU001006455 | AMEX60DDU001006455 |
| AMEX60DDU001006458 | AMEX60DDU001006458 |
| AMEX60DDU001006473 | AMEX60DDU001006473 |
| AMEX60DDU001006547 | AMEX60DDU001006547 |
| AMEX60DDU001006614 | AMEX60DDU001006614 |
| AMEX60DDU001006646 | AMEX60DDU001006646 |
| AMEX60DDU001006800 | AMEX60DDU001006800 |
| AMEX60DDU001006856 | AMEX60DDU001006856 |
| AMEX60DDU001006860 | AMEX60DDU001006860 |
| AMEX60DDU001006925 | AMEX60DDU001006925 |

| | |
| --- | --- |
| AMEX60DDU001007070 | AMEX60DDU001007070 |
| AMEX60DDU001007097 | AMEX60DDU001007097 |
| AMEX60DDU001007129 | AMEX60DDU001007129 |
| AMEX60DDU001007135 | AMEX60DDU001007135 |
| AMEX60DDU001007183 | AMEX60DDU001007183 |
| AMEX60DDU001007243 | AMEX60DDU001007243 |
| AMEX60DDU001007271 | LOC107983780[nr] |
| AMEX60DDU001007282 | LOC108718530[nr] |
| AMEX60DDU001007300 | AMEX60DDU001007300 |
| AMEX60DDU001007628 | AMEX60DDU001007628 |
| AMEX60DDU001007709 | AMEX60DDU001007709 |
| AMEX60DDU001007791 | AMEX60DDU001007791 |
| AMEX60DDU001007798 | LOC113073888[nr] |
| AMEX60DDU001007799 | LOC112545447[nr] |
| AMEX60DDU001007907 | AMEX60DDU001007907 |
| AMEX60DDU001008049 | AMEX60DDU001008049 |
| AMEX60DDU001008170 | AMEX60DDU001008170 |
| AMEX60DDU001008176 | AMEX60DDU001008176 |
| AMEX60DDU001008190 | AMEX60DDU001008190 |
| AMEX60DDU001008223 | AMEX60DDU001008223 |
| AMEX60DDU001008284 | AMEX60DDU001008284 |
| AMEX60DDU001008295 | AMEX60DDU001008295 |
| AMEX60DDU001008325 | AMEX60DDU001008325 |
| AMEX60DDU001008403 | AMEX60DDU001008403 |
| AMEX60DDU001008426 | UY3_04330[nr] |
| AMEX60DDU001008430 | AMEX60DDU001008430 |
| AMEX60DDU001008443 | AMEX60DDU001008443 |
| AMEX60DDU001008464 | LOC109951735[nr] |
| AMEX60DDU001008657 | AMEX60DDU001008657 |
| AMEX60DDU001008677 | AMEX60DDU001008677 |
| AMEX60DDU001008739 | AMEX60DDU001008739 |
| AMEX60DDU001008766 | AMEX60DDU001008766 |
| AMEX60DDU001008786 | AMEX60DDU001008786 |
| AMEX60DDU001008830 | AMEX60DDU001008830 |
| AMEX60DDU001008868 | AMEX60DDU001008868 |
| AMEX60DDU001008919 | AMEX60DDU001008919 |
| AMEX60DDU001008985 | AMEX60DDU001008985 |
| AMEX60DDU001008994 | AMEX60DDU001008994 |
| AMEX60DDU001009039 | AMEX60DDU001009039 |
| AMEX60DDU001009057 | AMEX60DDU001009057 |
| AMEX60DDU001009069 | AMEX60DDU001009069 |
| AMEX60DDU001009115 | AMEX60DDU001009115 |
| AMEX60DDU001009173 | LOC104870615[nr] |
| AMEX60DDU001009232 | AMEX60DDU001009232 |
| AMEX60DDU001009277 | LOC115098268[nr] |

| | |
| --- | --- |
| AMEX60DDU001009286 | AMEX60DDU001009286 |
| AMEX60DDU001009322 | AMEX60DDU001009322 |
| AMEX60DDU001009382 | AMEX60DDU001009382 |
| AMEX60DDU001009551 | AMEX60DDU001009551 |
| AMEX60DDU001009655 | NOL6[nr] |
| AMEX60DDU001009659 | AMEX60DDU001009659 |
| AMEX60DDU001009674 | AMEX60DDU001009674 |
| AMEX60DDU001009707 | AMEX60DDU001009707 |
| AMEX60DDU001009766 | AMEX60DDU001009766 |
| AMEX60DDU001009826 | AMEX60DDU001009826 |
| AMEX60DDU001009848 | AMEX60DDU001009848 |
| AMEX60DDU001009851 | AMEX60DDU001009851 |
| AMEX60DDU001009918 | AMEX60DDU001009918 |
| AMEX60DDU001010146 | AMEX60DDU001010146 |
| AMEX60DDU001010150 | DPX16_12726[nr] |
| AMEX60DDU001010245 | AMEX60DDU001010245 |
| AMEX60DDU001010339 | AMEX60DDU001010339 |
| AMEX60DDU001010366 | AMEX60DDU001010366 |
| AMEX60DDU001010379 | CCDC57[nr] |
| AMEX60DDU001010472 | AMEX60DDU001010472 |
| AMEX60DDU001010519 | AMEX60DDU001010519 |
| AMEX60DDU001010527 | AMEX60DDU001010527 |
| AMEX60DDU001010541 | AMEX60DDU001010541 |
| AMEX60DDU001010774 | AMEX60DDU001010774 |
| AMEX60DDU001010856 | LOC104691229[nr]\|RASA4[hs] |
| AMEX60DDU001010896 | AMEX60DDU001010896 |
| AMEX60DDU001010914 | AMEX60DDU001010914 |
| AMEX60DDU001010918 | AMEX60DDU001010918 |
| AMEX60DDU001010928 | LOC106731654[nr] |
| AMEX60DDU001010965 | AMEX60DDU001010965 |
| AMEX60DDU001011016 | AMEX60DDU001011016 |
| AMEX60DDU001011032 | AMEX60DDU001011032 |
| AMEX60DDU001011150 | LOC115080906[nr] |
| AMEX60DDU001011160 | AMEX60DDU001011160 |
| AMEX60DDU001011198 | AMEX60DDU001011198 |
| AMEX60DDU001011216 | AMEX60DDU001011216 |
| AMEX60DDU001011309 | AMEX60DDU001011309 |
| AMEX60DDU001011394 | AMEX60DDU001011394 |
| AMEX60DDU001011415 | AMEX60DDU001011415 |
| AMEX60DDU001011458 | AMEX60DDU001011458 |
| AMEX60DDU001011490 | AMEX60DDU001011490 |
| AMEX60DDU001011516 | AMEX60DDU001011516 |
| AMEX60DDU001011532 | AMEX60DDU001011532 |
| AMEX60DDU001011618 | L1TD1-LIKE[nr] |
| AMEX60DDU001011640 | AMEX60DDU001011640 |

| | |
| --- | --- |
| AMEX60DDU001011670 | AMEX60DDU001011670 |
| AMEX60DDU001011678 | AMEX60DDU001011678 |
| AMEX60DDU001011769 | AMEX60DDU001011769 |
| AMEX60DDU001011806 | AMEX60DDU001011806 |
| AMEX60DDU001011836 | AMEX60DDU001011836 |
| AMEX60DDU001011847 | DPX16_22664[nr]|RTL1[hs] |
| AMEX60DDU001011867 | AMEX60DDU001011867 |
| AMEX60DDU001011918 | AMEX60DDU001011918 |
| AMEX60DDU001011954 | AMEX60DDU001011954 |
| AMEX60DDU001011965 | LOC115383123[nr] |
| AMEX60DDU001012027 | AMEX60DDU001012027 |
| AMEX60DDU001012145 | AMEX60DDU001012145 |
| AMEX60DDU001012159 | AMEX60DDU001012159 |
| AMEX60DDU001012243 | AMEX60DDU001012243 |
| AMEX60DDU001012259 | AMEX60DDU001012259 |
| AMEX60DDU001012312 | AMEX60DDU001012312 |
| AMEX60DDU001012521 | AMEX60DDU001012521 |
| AMEX60DDU001012570 | AMEX60DDU001012570 |
| AMEX60DDU001012596 | AMEX60DDU001012596 |
| AMEX60DDU001012724 | AMEX60DDU001012724 |
| AMEX60DDU001012725 | AMEX60DDU001012725 |
| AMEX60DDU001012727 | AMEX60DDU001012727 |
| AMEX60DDU001012783 | AMEX60DDU001012783 |
| AMEX60DDU001012796 | AMEX60DDU001012796 |
| AMEX60DDU001012808 | AMEX60DDU001012808 |
| AMEX60DDU001012832 | AMEX60DDU001012832 |
| AMEX60DDU001012839 | UBE2O |
| AMEX60DDU001012954 | AMEX60DDU001012954 |
| AMEX60DDU001012965 | LOC115396492[nr] |
| AMEX60DDU001013025 | AMEX60DDU001013025 |
| AMEX60DDU001013063 | AMEX60DDU001013063 |
| AMEX60DDU001013170 | AMEX60DDU001013170 |
| AMEX60DDU001013179 | AMEX60DDU001013179 |
| AMEX60DDU001013268 | LOC107125165[nr] |
| AMEX60DDU001013280 | AMEX60DDU001013280 |
| AMEX60DDU001013325 | AMEX60DDU001013325 |
| AMEX60DDU001013425 | AMEX60DDU001013425 |
| AMEX60DDU001013550 | AMEX60DDU001013550 |
| AMEX60DDU001013588 | AMEX60DDU001013588 |
| AMEX60DDU001013604 | AMEX60DDU001013604 |
| AMEX60DDU001013637 | AMEX60DDU001013637 |
| AMEX60DDU001013669 | AMEX60DDU001013669 |
| AMEX60DDU001013746 | AMEX60DDU001013746 |
| AMEX60DDU001013751 | AMEX60DDU001013751 |
| AMEX60DDU001013772 | AMEX60DDU001013772 |

| | |
|---|---|
| AMEX60DDU001013892 | LOC103278924[nr] |
| AMEX60DDU001013934 | AMEX60DDU001013934 |
| AMEX60DDU001013983 | AMEX60DDU001013983 |
| AMEX60DDU001014102 | AMEX60DDU001014102 |
| AMEX60DDU001014129 | AMEX60DDU001014129 |
| AMEX60DDU001014322 | AMEX60DDU001014322 |
| AMEX60DDU001014329 | AMEX60DDU001014329 |
| AMEX60DDU001014528 | AMEX60DDU001014528 |
| AMEX60DDU001014572 | AMEX60DDU001014572 |
| AMEX60DDU001014594 | AMEX60DDU001014594 |
| AMEX60DDU001014609 | AMEX60DDU001014609 |
| AMEX60DDU001014623 | AMEX60DDU001014623 |
| AMEX60DDU001014634 | AMEX60DDU001014634 |
| AMEX60DDU001014717 | AMEX60DDU001014717 |
| AMEX60DDU001014724 | AMEX60DDU001014724 |
| AMEX60DDU001014732 | AMEX60DDU001014732 |
| AMEX60DDU001014795 | AMEX60DDU001014795 |
| AMEX60DDU001014837 | AMEX60DDU001014837 |
| AMEX60DDU001014906 | AMEX60DDU001014906 |
| AMEX60DDU001014947 | AMEX60DDU001014947 |
| AMEX60DDU001014960 | AMEX60DDU001014960 |
| AMEX60DDU001014988 | AMEX60DDU001014988 |
| AMEX60DDU001015026 | AMEX60DDU001015026 |
| AMEX60DDU001015059 | AMEX60DDU001015059 |
| AMEX60DDU001015135 | AMEX60DDU001015135 |
| AMEX60DDU001015232 | AMEX60DDU001015232 |
| AMEX60DDU001015317 | AMEX60DDU001015317 |
| AMEX60DDU001015365 | AMEX60DDU001015365 |
| AMEX60DDU001015658 | AMEX60DDU001015658 |
| AMEX60DDU001015709 | AMEX60DDU001015709 |
| AMEX60DDU001015789 | AMEX60DDU001015789 |
| AMEX60DDU001015795 | XELAEV_18046794MG[nr] |
| AMEX60DDU001015805 | AMEX60DDU001015805 |
| AMEX60DDU001015857 | LOC112543511[nr] |
| AMEX60DDU001016003 | AMEX60DDU001016003 |
| AMEX60DDU001016016 | AMEX60DDU001016016 |
| AMEX60DDU001016091 | AMEX60DDU001016091 |
| AMEX60DDU001016097 | AMEX60DDU001016097 |
| AMEX60DDU001016225 | LOC115470873[nr]\|NAE1[hs] |
| AMEX60DDU001016334 | AMEX60DDU001016334 |
| AMEX60DDU001016439 | AMEX60DDU001016439 |
| AMEX60DDU001016495 | LOC102461666[nr] |
| AMEX60DDU001016528 | AMEX60DDU001016528 |
| AMEX60DDU001016659 | ABI1 |
| AMEX60DDU001016673 | GSONMT00045911001[nr] |

| | |
| --- | --- |
| AMEX60DDU001016730 | AMEX60DDU001016730 |
| AMEX60DDU001016743 | AMEX60DDU001016743 |
| AMEX60DDU001016756 | AMEX60DDU001016756 |
| AMEX60DDU001016805 | AMEX60DDU001016805 |
| AMEX60DDU001016820 | AMEX60DDU001016820 |
| AMEX60DDU001016853 | AMEX60DDU001016853 |
| AMEX60DDU001016933 | AMEX60DDU001016933 |
| AMEX60DDU001016962 | AMEX60DDU001016962 |
| AMEX60DDU001016965 | AMEX60DDU001016965 |
| AMEX60DDU001016988 | AMEX60DDU001016988 |
| AMEX60DDU001016995 | AMEX60DDU001016995 |
| AMEX60DDU001017109 | AMEX60DDU001017109 |
| AMEX60DDU001017143 | N/A |
| AMEX60DDU001017272 | AMEX60DDU001017272 |
| AMEX60DDU001017321 | LOC106512230[nr] |
| AMEX60DDU001017328 | AMEX60DDU001017328 |
| AMEX60DDU001017376 | AMEX60DDU001017376 |
| AMEX60DDU001017469 | AMEX60DDU001017469 |
| AMEX60DDU001017511 | AMEX60DDU001017511 |
| AMEX60DDU001017557 | AMEX60DDU001017557 |
| AMEX60DDU001017578 | AMEX60DDU001017578 |
| AMEX60DDU001017592 | AMEX60DDU001017592 |
| AMEX60DDU001017598 | COL6A6.L[nr] |
| AMEX60DDU001017599 | AMEX60DDU001017599 |
| AMEX60DDU001017635 | AMEX60DDU001017635 |
| AMEX60DDU001017718 | AMEX60DDU001017718 |
| AMEX60DDU001017741 | PARPI_0024169[nr] |
| AMEX60DDU001017775 | AMEX60DDU001017775 |
| AMEX60DDU001017793 | AMEX60DDU001017793 |
| AMEX60DDU001017830 | LOC112843268[nr] |
| AMEX60DDU001017888 | AMEX60DDU001017888 |
| AMEX60DDU001017959 | AMEX60DDU001017959 |
| AMEX60DDU001017986 | UY3_00202[nr] |
| AMEX60DDU001018048 | AMEX60DDU001018048 |
| AMEX60DDU001018078 | AMEX60DDU001018078 |
| AMEX60DDU001018125 | AMEX60DDU001018125 |
| AMEX60DDU001018154 | AMEX60DDU001018154 |
| AMEX60DDU001018156 | AMEX60DDU001018156 |
| AMEX60DDU001018190 | AMEX60DDU001018190 |
| AMEX60DDU001018251 | AMEX60DDU001018251 |
| AMEX60DDU001018252 | AMEX60DDU001018252 |
| AMEX60DDU001018344 | AMEX60DDU001018344 |
| AMEX60DDU001018366 | AMEX60DDU001018366 |
| AMEX60DDU001018517 | AMEX60DDU001018517 |
| AMEX60DDU001018520 | AMEX60DDU001018520 |

| | |
| --- | --- |
| AMEX60DDU001018579 | AMEX60DDU001018579 |
| AMEX60DDU001018584 | AMEX60DDU001018584 |
| AMEX60DDU001018607 | AMEX60DDU001018607 |
| AMEX60DDU001018672 | AMEX60DDU001018672 |
| AMEX60DDU001018711 | AMEX60DDU001018711 |
| AMEX60DDU001018776 | AMEX60DDU001018776 |
| AMEX60DDU001018794 | AMEX60DDU001018794 |
| AMEX60DDU001018878 | AMEX60DDU001018878 |
| AMEX60DDU001019001 | AMEX60DDU001019001 |
| AMEX60DDU001019034 | AMEX60DDU001019034 |
| AMEX60DDU001019070 | AMEX60DDU001019070 |
| AMEX60DDU001019079 | AMEX60DDU001019079 |
| AMEX60DDU001019114 | PARPI_0022647[nr] |
| AMEX60DDU001019122 | LOC112545658[nr] |
| AMEX60DDU001019224 | KDM5A |
| AMEX60DDU001019257 | AMEX60DDU001019257 |
| AMEX60DDU001019312 | AMEX60DDU001019312 |
| AMEX60DDU001019414 | LOC107385082[nr] |
| AMEX60DDU001019589 | AMEX60DDU001019589 |
| AMEX60DDU001019703 | AMEX60DDU001019703 |
| AMEX60DDU001019732 | AMEX60DDU001019732 |
| AMEX60DDU001019748 | AMEX60DDU001019748 |
| AMEX60DDU001019795 | AMEX60DDU001019795 |
| AMEX60DDU001019872 | AMEX60DDU001019872 |
| AMEX60DDU001019911 | AMEX60DDU001019911 |
| AMEX60DDU001020092 | ROHU_007131[nr] |
| AMEX60DDU001020183 | AMEX60DDU001020183 |
| AMEX60DDU001020199 | UY3_13665[nr] |
| AMEX60DDU001020221 | AMEX60DDU001020221 |
| AMEX60DDU001020227 | ARMT1[nr] |
| AMEX60DDU001020325 | AMEX60DDU001020325 |
| AMEX60DDU001020351 | AMEX60DDU001020351 |
| AMEX60DDU001020359 | AMEX60DDU001020359 |
| AMEX60DDU001020361 | AMEX60DDU001020361 |
| AMEX60DDU001020445 | AMEX60DDU001020445 |
| AMEX60DDU001020487 | AMEX60DDU001020487 |
| AMEX60DDU001020503 | AMEX60DDU001020503 |
| AMEX60DDU001020529 | AMEX60DDU001020529 |
| AMEX60DDU001020534 | AMEX60DDU001020534 |
| AMEX60DDU001020748 | AMEX60DDU001020748 |
| AMEX60DDU001020782 | AMEX60DDU001020782 |
| AMEX60DDU001020805 | AMEX60DDU001020805 |
| AMEX60DDU001020812 | D9C73_027967[nr] |
| AMEX60DDU001020850 | LOC106703295[nr] |
| AMEX60DDU001020962 | AMEX60DDU001020962 |

| | |
| --- | --- |
| AMEX60DDU001021014 | AMEX60DDU001021014 |
| AMEX60DDU001021075 | AMEX60DDU001021075 |
| AMEX60DDU001021146 | AMEX60DDU001021146 |
| AMEX60DDU001021163 | LOC115073449[nr] |
| AMEX60DDU001021209 | AMEX60DDU001021209 |
| AMEX60DDU001021298 | AMEX60DDU001021298 |
| AMEX60DDU001021333 | LOC109555349[nr]\|BMX[hs] |
| AMEX60DDU001021468 | AMEX60DDU001021468 |
| AMEX60DDU001021511 | AMEX60DDU001021511 |
| AMEX60DDU001021611 | LOC115080906[nr] |
| AMEX60DDU001021689 | LOC115084223[nr] |
| AMEX60DDU001021701 | AMEX60DDU001021701 |
| AMEX60DDU001021723 | AMEX60DDU001021723 |
| AMEX60DDU001021797 | AMEX60DDU001021797 |
| AMEX60DDU001021803 | LOC112543511[nr] |
| AMEX60DDU001022111 | AMEX60DDU001022111 |
| AMEX60DDU001022221 | AMEX60DDU001022221 |
| AMEX60DDU001022299 | AMEX60DDU001022299 |
| AMEX60DDU001022425 | AMEX60DDU001022425 |
| AMEX60DDU001022469 | AMEX60DDU001022469 |
| AMEX60DDU001022494 | AMEX60DDU001022494 |
| AMEX60DDU001022619 | AMEX60DDU001022619 |
| AMEX60DDU001022638 | AMEX60DDU001022638 |
| AMEX60DDU001022677 | AMEX60DDU001022677 |
| AMEX60DDU001022712 | AMEX60DDU001022712 |
| AMEX60DDU001022758 | AMEX60DDU001022758 |
| AMEX60DDU001022874 | AMEX60DDU001022874 |
| AMEX60DDU001022920 | E1301_TTI013099[nr] |
| AMEX60DDU001022921 | AMEX60DDU001022921 |
| AMEX60DDU001022978 | AMEX60DDU001022978 |
| AMEX60DDU001023022 | AMEX60DDU001023022 |
| AMEX60DDU001023050 | AMEX60DDU001023050 |
| AMEX60DDU001023068 | AMEX60DDU001023068 |
| AMEX60DDU001023134 | LOC114645567[nr] |
| AMEX60DDU001023250 | LOC115422500[nr]\|HARBI1[hs] |
| AMEX60DDU001023252 | AMEX60DDU001023252 |
| AMEX60DDU001023274 | AMEX60DDU001023274 |
| AMEX60DDU001023285 | AMEX60DDU001023285 |
| AMEX60DDU001023406 | AMEX60DDU001023406 |
| AMEX60DDU001023416 | E1301_TTI006344[nr] |
| AMEX60DDU001023610 | AMEX60DDU001023610 |
| AMEX60DDU001023629 | AMEX60DDU001023629 |
| AMEX60DDU001023640 | LOC106706602[nr] |
| AMEX60DDU001023739 | AMEX60DDU001023739 |
| AMEX60DDU001023749 | XELAEV_18025307MG[nr] |

| | |
| --- | --- |
| AMEX60DDU001023775 | AMEX60DDU001023775 |
| AMEX60DDU001023791 | AMEX60DDU001023791 |
| AMEX60DDU001023854 | AMEX60DDU001023854 |
| AMEX60DDU001023863 | LOC108719053[nr] |
| AMEX60DDU001024045 | AMEX60DDU001024045 |
| AMEX60DDU001024059 | CGPICR_020149[nr]\|LSM6[hs] |
| AMEX60DDU001024139 | AMEX60DDU001024139 |
| AMEX60DDU001024252 | AMEX60DDU001024252 |
| AMEX60DDU001024354 | AMEX60DDU001024354 |
| AMEX60DDU001024381 | AMEX60DDU001024381 |
| AMEX60DDU001024423 | AMEX60DDU001024423 |
| AMEX60DDU001024471 | AMEX60DDU001024471 |
| AMEX60DDU001024483 | AMEX60DDU001024483 |
| AMEX60DDU001024509 | LOC112543511[nr] |
| AMEX60DDU001024525 | AMEX60DDU001024525 |
| AMEX60DDU001024602 | AMEX60DDU001024602 |
| AMEX60DDU001024622 | AMEX60DDU001024622 |
| AMEX60DDU001024663 | AMEX60DDU001024663 |
| AMEX60DDU001024780 | UY3_13263[nr] |
| AMEX60DDU001024834 | IP6K3[nr] |
| AMEX60DDU001024922 | AMEX60DDU001024922 |
| AMEX60DDU001024957 | AMEX60DDU001024957 |
| AMEX60DDU001025003 | AMEX60DDU001025003 |
| AMEX60DDU001025111 | AMEX60DDU001025111 |
| AMEX60DDU001025119 | AMEX60DDU001025119 |
| AMEX60DDU001025145 | NUP107 |
| AMEX60DDU001025185 | UY3_13470[nr] |
| AMEX60DDU001025192 | AMEX60DDU001025192 |
| AMEX60DDU001025210 | AMEX60DDU001025210 |
| AMEX60DDU001025219 | AMEX60DDU001025219 |
| AMEX60DDU001025229 | AMEX60DDU001025229 |
| AMEX60DDU001025231 | AMEX60DDU001025231 |
| AMEX60DDU001025347 | AMEX60DDU001025347 |
| AMEX60DDU001025377 | AMEX60DDU001025377 |
| AMEX60DDU001025475 | AMEX60DDU001025475 |
| AMEX60DDU001025492 | UY3_02149[nr] |
| AMEX60DDU001025520 | AMEX60DDU001025520 |
| AMEX60DDU001025575 | AMEX60DDU001025575 |
| AMEX60DDU001025582 | AMEX60DDU001025582 |
| AMEX60DDU001025601 | LOC103050569[nr]\|MTHFD1[hs] |
| AMEX60DDU001025654 | AMEX60DDU001025654 |
| AMEX60DDU001025672 | XELAEV_18005240MG[nr] |
| AMEX60DDU001025679 | AMEX60DDU001025679 |
| AMEX60DDU001025873 | AMEX60DDU001025873 |
| AMEX60DDU001025969 | AMEX60DDU001025969 |

| | |
| --- | --- |
| AMEX60DDU001026014 | LOC102734062[nr]\|MCTP2[hs] |
| AMEX60DDU001026056 | PARPI_0007787[nr] |
| AMEX60DDU001026085 | AMEX60DDU001026085 |
| AMEX60DDU001026133 | AMEX60DDU001026133 |
| AMEX60DDU001026237 | AMEX60DDU001026237 |
| AMEX60DDU001026255 | AMEX60DDU001026255 |
| AMEX60DDU001026259 | AMEX60DDU001026259 |
| AMEX60DDU001026325 | AMEX60DDU001026325 |
| AMEX60DDU001026377 | AMEX60DDU001026377 |
| AMEX60DDU001026427 | AMEX60DDU001026427 |
| AMEX60DDU001026462 | AMEX60DDU001026462 |
| AMEX60DDU001026482 | AMEX60DDU001026482 |
| AMEX60DDU001026689 | LOC108716218[nr] |
| AMEX60DDU001026722 | AMEX60DDU001026722 |
| AMEX60DDU001026731 | AMEX60DDU001026731 |
| AMEX60DDU001026777 | AMEX60DDU001026777 |
| AMEX60DDU001026798 | LOC115097463[nr] |
| AMEX60DDU001026849 | AMEX60DDU001026849 |
| AMEX60DDU001026985 | AMEX60DDU001026985 |
| AMEX60DDU001027011 | AMEX60DDU001027011 |
| AMEX60DDU001027033 | LOC102461666[nr] |
| AMEX60DDU001027070 | AMEX60DDU001027070 |
| AMEX60DDU001027157 | LOC111559199[nr] |
| AMEX60DDU001027213 | AMEX60DDU001027213 |
| AMEX60DDU001027308 | AMEX60DDU001027308 |
| AMEX60DDU001027402 | AMEX60DDU001027402 |
| AMEX60DDU001027430 | AMEX60DDU001027430 |
| AMEX60DDU001027453 | AMEX60DDU001027453 |
| AMEX60DDU001027487 | PARPI_0001188[nr]\|TOX2[hs] |
| AMEX60DDU001027488 | AMEX60DDU001027488 |
| AMEX60DDU001027669 | AMEX60DDU001027669 |
| AMEX60DDU001027741 | AMEX60DDU001027741 |
| AMEX60DDU001027812 | AMEX60DDU001027812 |
| AMEX60DDU001027853 | NUP107[hs] |
| AMEX60DDU001027972 | AMEX60DDU001027972 |
| AMEX60DDU001027982 | AMEX60DDU001027982 |
| AMEX60DDU001027991 | AMEX60DDU001027991 |
| AMEX60DDU001028020 | AMEX60DDU001028020 |
| AMEX60DDU001028045 | AMEX60DDU001028045 |
| AMEX60DDU001028078 | AMEX60DDU001028078 |
| AMEX60DDU001028091 | PARPI_0008349[nr] |
| AMEX60DDU001028122 | AMEX60DDU001028122 |
| AMEX60DDU001028140 | AMEX60DDU001028140 |
| AMEX60DDU001028145 | CCDC138 |
| AMEX60DDU001028164 | AMEX60DDU001028164 |

| | |
| --- | --- |
| AMEX60DDU001028269 | AMEX60DDU001028269 |
| AMEX60DDU001028300 | AMEX60DDU001028300 |
| AMEX60DDU001028302 | AMEX60DDU001028302 |
| AMEX60DDU001028317 | AMEX60DDU001028317 |
| AMEX60DDU001028389 | AMEX60DDU001028389 |
| AMEX60DDU001028461 | AMEX60DDU001028461 |
| AMEX60DDU001028582 | LOC102462795[nr] |
| AMEX60DDU001028623 | AMEX60DDU001028623 |
| AMEX60DDU001028694 | AMEX60DDU001028694 |
| AMEX60DDU001028741 | AMEX60DDU001028741 |
| AMEX60DDU001028764 | AMEX60DDU001028764 |
| AMEX60DDU001028862 | AMEX60DDU001028862 |
| AMEX60DDU001029034 | AMEX60DDU001029034 |
| AMEX60DDU001029048 | AMEX60DDU001029048 |
| AMEX60DDU001029082 | AMEX60DDU001029082 |
| AMEX60DDU001029130 | AMEX60DDU001029130 |
| AMEX60DDU001029151 | AMEX60DDU001029151 |
| AMEX60DDU001029221 | AMEX60DDU001029221 |
| AMEX60DDU001029287 | AMEX60DDU001029287 |
| AMEX60DDU001029370 | AMEX60DDU001029370 |
| AMEX60DDU001029397 | AMEX60DDU001029397 |
| AMEX60DDU001029451 | AMEX60DDU001029451 |
| AMEX60DDU001029618 | AMEX60DDU001029618 |
| AMEX60DDU001029646 | AMEX60DDU001029646 |
| AMEX60DDU001029723 | LOC110070661[nr] |
| AMEX60DDU001029756 | AMEX60DDU001029756 |
| AMEX60DDU001029819 | AMEX60DDU001029819 |
| AMEX60DDU001029872 | DHX36.S[nr] |
| AMEX60DDU001029895 | AMEX60DDU001029895 |
| AMEX60DDU001029950 | AMEX60DDU001029950 |
| AMEX60DDU001029993 | AMEX60DDU001029993 |
| AMEX60DDU001030283 | AMEX60DDU001030283 |
| AMEX60DDU001030402 | AMEX60DDU001030402 |
| AMEX60DDU001030411 | AMEX60DDU001030411 |
| AMEX60DDU001030479 | AMEX60DDU001030479 |
| AMEX60DDU001030507 | AMEX60DDU001030507 |
| AMEX60DDU001030532 | AMEX60DDU001030532 |
| AMEX60DDU001030581 | AMEX60DDU001030581 |
| AMEX60DDU001030687 | AMEX60DDU001030687 |
| AMEX60DDU001030689 | AMEX60DDU001030689 |
| AMEX60DDU001030740 | AMEX60DDU001030740 |
| AMEX60DDU001030809 | AMEX60DDU001030809 |
| AMEX60DDU001030815 | AMEX60DDU001030815 |
| AMEX60DDU001030872 | L1TD1-LIKE[nr] |
| AMEX60DDU001030908 | AMEX60DDU001030908 |

| | |
|---|---|
| AMEX60DDU001030916 | AMEX60DDU001030916 |
| AMEX60DDU001030938 | AMEX60DDU001030938 |
| AMEX60DDU001030948 | AMEX60DDU001030948 |
| AMEX60DDU001030968 | AMEX60DDU001030968 |
| AMEX60DDU001030987 | AMEX60DDU001030987 |
| AMEX60DDU001031042 | AMEX60DDU001031042 |
| AMEX60DDU001031054 | AMEX60DDU001031054 |
| AMEX60DDU001031077 | AMEX60DDU001031077 |
| AMEX60DDU001031159 | AMEX60DDU001031159 |
| AMEX60DDU001031166 | AMEX60DDU001031166 |
| AMEX60DDU001031182 | GSONMT00045911001[nr] |
| AMEX60DDU001031213 | AMEX60DDU001031213 |
| AMEX60DDU001031235 | AMEX60DDU001031235 |
| AMEX60DDU001031277 | LOC115460730[nr] |
| AMEX60DDU001031318 | AMEX60DDU001031318 |
| AMEX60DDU001031320 | AMEX60DDU001031320 |
| AMEX60DDU001031493 | AMEX60DDU001031493 |
| AMEX60DDU001031573 | AMEX60DDU001031573 |
| AMEX60DDU001031611 | AMEX60DDU001031611 |
| AMEX60DDU001031670 | AMEX60DDU001031670 |
| AMEX60DDU001031740 | AMEX60DDU001031740 |
| AMEX60DDU001031755 | AMEX60DDU001031755 |
| AMEX60DDU001031795 | AMEX60DDU001031795 |
| AMEX60DDU001031801 | AMEX60DDU001031801 |
| AMEX60DDU001031846 | AMEX60DDU001031846 |
| AMEX60DDU001032013 | AMEX60DDU001032013 |
| AMEX60DDU001032050 | AMEX60DDU001032050 |
| AMEX60DDU001032142 | AMEX60DDU001032142 |
| AMEX60DDU001032238 | AMEX60DDU001032238 |
| AMEX60DDU001032314 | AMEX60DDU001032314 |
| AMEX60DDU001032315 | GSONMT00025449001[nr] |
| AMEX60DDU001032322 | AMEX60DDU001032322 |
| AMEX60DDU001032328 | AMEX60DDU001032328 |
| AMEX60DDU001032379 | AMEX60DDU001032379 |
| AMEX60DDU001032395 | AMEX60DDU001032395 |
| AMEX60DDU001032405 | AMEX60DDU001032405 |
| AMEX60DDU001032432 | AMEX60DDU001032432 |
| AMEX60DDU001032498 | AMEX60DDU001032498 |
| AMEX60DDU001032716 | AMEX60DDU001032716 |
| AMEX60DDU001032804 | AMEX60DDU001032804 |
| AMEX60DDU001032878 | AMEX60DDU001032878 |
| AMEX60DDU001032888 | AMEX60DDU001032888 |
| AMEX60DDU001032914 | AMEX60DDU001032914 |
| AMEX60DDU001032959 | AMEX60DDU001032959 |
| AMEX60DDU001033033 | AMEX60DDU001033033 |

| | |
| --- | --- |
| AMEX60DDU001033065 | LOC115415375[nr] |
| AMEX60DDU001033121 | AMEX60DDU001033121 |
| AMEX60DDU001033171 | AMEX60DDU001033171 |
| AMEX60DDU001033194 | AMEX60DDU001033194 |
| AMEX60DDU001033198 | AMEX60DDU001033198 |
| AMEX60DDU001033208 | AMEX60DDU001033208 |
| AMEX60DDU001033217 | LOC115572840[nr] |
| AMEX60DDU001033229 | AMEX60DDU001033229 |
| AMEX60DDU001033242 | AMEX60DDU001033242 |
| AMEX60DDU001033361 | AMEX60DDU001033361 |
| AMEX60DDU001033493 | AMEX60DDU001033493 |
| AMEX60DDU001033530 | LOC114569035[nr] |
| AMEX60DDU001033544 | AMEX60DDU001033544 |
| AMEX60DDU001033586 | AMEX60DDU001033586 |
| AMEX60DDU001033669 | AMEX60DDU001033669 |
| AMEX60DDU001033743 | AMEX60DDU001033743 |
| AMEX60DDU001033752 | AMEX60DDU001033752 |
| AMEX60DDU001033765 | AMEX60DDU001033765 |
| AMEX60DDU001033770 | AMEX60DDU001033770 |
| AMEX60DDU001033802 | COL6A6.L[nr] |
| AMEX60DDU001033879 | AMEX60DDU001033879 |
| AMEX60DDU001033915 | LOC114021760[nr]\|LOC105373926[hs] |
| AMEX60DDU001033949 | AMEX60DDU001033949 |
| AMEX60DDU001034011 | AMEX60DDU001034011 |
| AMEX60DDU001034013 | AMEX60DDU001034013 |
| AMEX60DDU001034021 | AMEX60DDU001034021 |
| AMEX60DDU001034057 | AMEX60DDU001034057 |
| AMEX60DDU001034095 | AMEX60DDU001034095 |
| AMEX60DDU001034128 | AMEX60DDU001034128 |
| AMEX60DDU001034134 | AMEX60DDU001034134 |
| AMEX60DDU001034153 | AMEX60DDU001034153 |
| AMEX60DDU001034164 | AMEX60DDU001034164 |
| AMEX60DDU001034194 | AMEX60DDU001034194 |
| AMEX60DDU001034206 | AMEX60DDU001034206 |
| AMEX60DDU001034244 | AMEX60DDU001034244 |
| AMEX60DDU001034265 | AMEX60DDU001034265 |
| AMEX60DDU001034300 | AMEX60DDU001034300 |
| AMEX60DDU001034310 | AMEX60DDU001034310 |
| AMEX60DDU001034343 | AMEX60DDU001034343 |
| AMEX60DDU001034375 | AMEX60DDU001034375 |
| AMEX60DDU001034387 | AMEX60DDU001034387 |
| AMEX60DDU001034520 | AMEX60DDU001034520 |
| AMEX60DDU001034656 | LOC108710362[nr] |
| AMEX60DDU001034682 | AMEX60DDU001034682 |
| AMEX60DDU001034781 | AMEX60DDU001034781 |

| | |
| --- | --- |
| AMEX60DDU001034796 | AMEX60DDU001034796 |
| AMEX60DDU001034801 | AMEX60DDU001034801 |
| AMEX60DDU001034920 | AMEX60DDU001034920 |
| AMEX60DDU001034922 | AMEX60DDU001034922 |
| AMEX60DDU001034969 | AMEX60DDU001034969 |
| AMEX60DDU001035028 | AMEX60DDU001035028 |
| AMEX60DDU001035123 | AMEX60DDU001035123 |
| AMEX60DDU001035155 | AMEX60DDU001035155 |
| AMEX60DDU001035284 | AMEX60DDU001035284 |
| AMEX60DDU001035323 | AMEX60DDU001035323 |
| AMEX60DDU001035326 | AMEX60DDU001035326 |
| AMEX60DDU001035352 | AMEX60DDU001035352 |
| AMEX60DDU001035414 | AMEX60DDU001035414 |
| AMEX60DDU001035460 | AMEX60DDU001035460 |
| AMEX60DDU001035489 | AMEX60DDU001035489 |
| AMEX60DDU001035499 | AMEX60DDU001035499 |
| AMEX60DDU001035546 | LOC106704867[nr] |
| AMEX60DDU001035550 | AMEX60DDU001035550 |
| AMEX60DDU001035676 | AMEX60DDU001035676 |
| AMEX60DDU001035749 | LOC115384260[nr] |
| AMEX60DDU001035896 | AMEX60DDU001035896 |
| AMEX60DDU001035970 | AMEX60DDU001035970 |
| AMEX60DDU001036023 | LOC106705246[nr] |
| AMEX60DDU001036175 | AMEX60DDU001036175 |
| AMEX60DDU001036238 | AMEX60DDU001036238 |
| AMEX60DDU001036300 | D9C73_006019[nr] |
| AMEX60DDU001036334 | AMEX60DDU001036334 |
| AMEX60DDU001036447 | AMEX60DDU001036447 |
| AMEX60DDU001036456 | AMEX60DDU001036456 |
| AMEX60DDU001036671 | LOC115139094[nr] |
| AMEX60DDU001036686 | AMEX60DDU001036686 |
| AMEX60DDU001036869 | AMEX60DDU001036869 |
| AMEX60DDU001036904 | AMEX60DDU001036904 |
| AMEX60DDU001036974 | AMEX60DDU001036974 |
| AMEX60DDU001036999 | AMEX60DDU001036999 |
| AMEX60DDU001037058 | LOC108790910[nr] |
| AMEX60DDU001037064 | AMEX60DDU001037064 |
| AMEX60DDU001037068 | AMEX60DDU001037068 |
| AMEX60DDU001037076 | AMEX60DDU001037076 |
| AMEX60DDU001037095 | AMEX60DDU001037095 |
| AMEX60DDU001037099 | LOC116037199[nr] |
| AMEX60DDU001037240 | HNRNPL |
| AMEX60DDU001037251 | AMEX60DDU001037251 |
| AMEX60DDU001037332 | AMEX60DDU001037332 |
| AMEX60DDU001037345 | AMEX60DDU001037345 |

| | |
|---|---|
| AMEX60DDU001037373 | AMEX60DDU001037373 |
| AMEX60DDU001037423 | LOC115458165[nr]\|CASR[hs] |
| AMEX60DDU001037436 | AMEX60DDU001037436 |
| AMEX60DDU001037500 | AMEX60DDU001037500 |
| AMEX60DDU001037627 | AMEX60DDU001037627 |
| AMEX60DDU001037662 | LOC108698892[nr] |
| AMEX60DDU001037680 | AMEX60DDU001037680 |
| AMEX60DDU001037734 | AMEX60DDU001037734 |
| AMEX60DDU001037764 | AMEX60DDU001037764 |
| AMEX60DDU001037837 | AMEX60DDU001037837 |
| AMEX60DDU001037883 | AMEX60DDU001037883 |
| AMEX60DDU001037940 | ORF2P[nr] |
| AMEX60DDU001037961 | AMEX60DDU001037961 |
| AMEX60DDU001038000 | AMEX60DDU001038000 |
| AMEX60DDU001038008 | AMEX60DDU001038008 |
| AMEX60DDU001038043 | LOC107375903[nr] |
| AMEX60DDU001038168 | LOC110367967[nr] |
| AMEX60DDU001038182 | LOC112545273[nr] |
| AMEX60DDU001038204 | AMEX60DDU001038204 |
| AMEX60DDU001038222 | AMEX60DDU001038222 |
| AMEX60DDU001038292 | AMEX60DDU001038292 |
| AMEX60DDU001038382 | AMEX60DDU001038382 |
| AMEX60DDU001038391 | CFAP46[nr] |
| AMEX60DDU001038427 | AMEX60DDU001038427 |
| AMEX60DDU001038429 | AMEX60DDU001038429 |
| AMEX60DDU001038455 | LOC114459111[nr]\|ENV[hs] |
| AMEX60DDU001038465 | AMEX60DDU001038465 |
| AMEX60DDU001038513 | AMEX60DDU001038513 |
| AMEX60DDU001038514 | AMEX60DDU001038514 |
| AMEX60DDU001038600 | AMEX60DDU001038600 |
| AMEX60DDU001038658 | AMEX60DDU001038658 |
| AMEX60DDU001038880 | AMEX60DDU001038880 |
| AMEX60DDU001039114 | AMEX60DDU001039114 |
| AMEX60DDU001039124 | AMEX60DDU001039124 |
| AMEX60DDU001039150 | AMEX60DDU001039150 |
| AMEX60DDU001039156 | ROHU_016906[nr] |
| AMEX60DDU001039164 | LOC112545658[nr] |
| AMEX60DDU001039227 | COG7 |
| AMEX60DDU001039242 | AMEX60DDU001039242 |
| AMEX60DDU001039243 | DPX16_17940[nr] |
| AMEX60DDU001039287 | AMEX60DDU001039287 |
| AMEX60DDU001039289 | SYNE1 |
| AMEX60DDU001039290 | AMEX60DDU001039290 |
| AMEX60DDU001039333 | LOC107375903[nr] |
| AMEX60DDU001039414 | AMEX60DDU001039414 |

| | |
|---|---|
| AMEX60DDU001039452 | AMEX60DDU001039452 |
| AMEX60DDU001039508 | AMEX60DDU001039508 |
| AMEX60DDU001039509 | AMEX60DDU001039509 |
| AMEX60DDU001039561 | LOC115088534[nr]\|HARBI1[hs] |
| AMEX60DDU001039585 | AMEX60DDU001039585 |
| AMEX60DDU001039591 | LOC108717197[nr] |
| AMEX60DDU001039645 | AMEX60DDU001039645 |
| AMEX60DDU001039704 | AMEX60DDU001039704 |
| AMEX60DDU001039818 | AMEX60DDU001039818 |
| AMEX60DDU001039878 | AMEX60DDU001039878 |
| AMEX60DDU001039893 | AMEX60DDU001039893 |
| AMEX60DDU001039905 | AMEX60DDU001039905 |
| AMEX60DDU001039970 | ROHU_000406[nr] |
| AMEX60DDU001040066 | AMEX60DDU001040066 |
| AMEX60DDU001040162 | AMEX60DDU001040162 |
| AMEX60DDU001040172 | AMEX60DDU001040172 |
| AMEX60DDU001040189 | PARPI_0021657[nr] |
| AMEX60DDU001040225 | AMEX60DDU001040225 |
| AMEX60DDU001040256 | AMEX60DDU001040256 |
| AMEX60DDU001040317 | AMEX60DDU001040317 |
| AMEX60DDU001040362 | AMEX60DDU001040362 |
| AMEX60DDU001040386 | LOC102462795[nr] |
| AMEX60DDU001040413 | AMEX60DDU001040413 |
| AMEX60DDU001040523 | LOC108785065[nr] |
| AMEX60DDU001040529 | AMEX60DDU001040529 |
| AMEX60DDU001040592 | AMEX60DDU001040592 |
| AMEX60DDU001040672 | LOC103278924[nr] |
| AMEX60DDU001040681 | AMEX60DDU001040681 |
| AMEX60DDU001040713 | AMEX60DDU001040713 |
| AMEX60DDU001040834 | AMEX60DDU001040834 |
| AMEX60DDU001041025 | AMEX60DDU001041025 |
| AMEX60DDU001041094 | AMEX60DDU001041094 |
| AMEX60DDU001041235 | AMEX60DDU001041235 |
| AMEX60DDU001041368 | AMEX60DDU001041368 |
| AMEX60DDU001041415 | AMEX60DDU001041415 |
| AMEX60DDU001041463 | N/A |
| AMEX60DDU001041514 | AMEX60DDU001041514 |
| AMEX60DDU001041580 | AMEX60DDU001041580 |
| AMEX60DDU001041594 | AMEX60DDU001041594 |
| AMEX60DDU001041674 | LOC108794949[nr] |
| AMEX60DDU001041686 | AMEX60DDU001041686 |
| AMEX60DDU001041941 | AMEX60DDU001041941 |
| AMEX60DDU001041956 | AMEX60DDU001041956 |
| AMEX60DDU001041989 | LOC107087860[nr]\|ATAD1[hs] |
| AMEX60DDU001042056 | AMEX60DDU001042056 |

| | |
|---|---|
| AMEX60DDU001042069 | LOC106702022[nr]\|ENV[hs] |

| sampleA | sampleB | baseMeanA | baseMeanB | baseMean | log2FoldChange |
| --- | --- | --- | --- | --- | --- |
| homeostatic | 9dpa | 524.1889011 | 4526.369245 | 2525.279073 | 3.109308214 |
| homeostatic | 9dpa | 118.2611553 | 5098.028763 | 2608.144959 | 5.42826765 |
| homeostatic | 9dpa | 61.87908419 | 3844.638328 | 1953.258706 | 5.958586407 |
| homeostatic | 9dpa | 869.486061 | 21876.04577 | 11372.76592 | 4.652975584 |
| homeostatic | 9dpa | 61.78907577 | 1474.560878 | 768.1749769 | 4.568566729 |
| homeostatic | 9dpa | 141.3331981 | 843.3747844 | 492.3539912 | 2.570277144 |
| homeostatic | 9dpa | 57.01527471 | 2014.199965 | 1035.60762 | 5.141524553 |
| homeostatic | 9dpa | 45.138148 | 4772.560506 | 2408.849327 | 6.725535976 |
| homeostatic | 9dpa | 217.0929131 | 1279.758147 | 748.4255298 | 2.558155524 |
| homeostatic | 9dpa | 101.785275 | 970.4195904 | 536.1024327 | 3.254456771 |
| homeostatic | 9dpa | 5359.984851 | 31066.332 | 18213.15843 | 2.535238284 |
| homeostatic | 9dpa | 23.32257708 | 1703.918177 | 863.6203768 | 6.199707984 |
| homeostatic | 9dpa | 370.031153 | 11911.91772 | 6140.974437 | 5.009065524 |
| homeostatic | 9dpa | 48.78109699 | 471.5733849 | 260.1772409 | 3.272073523 |
| homeostatic | 9dpa | 199.3396081 | 2270.858008 | 1235.098808 | 3.510281891 |
| homeostatic | 9dpa | 85.6514489 | 706.4527402 | 396.0520945 | 3.044690074 |
| homeostatic | 9dpa | 7.560376562 | 1219.971457 | 613.765917 | 7.343003329 |
| homeostatic | 9dpa | 283.8621741 | 1261.893768 | 772.8779709 | 2.157230276 |
| homeostatic | 9dpa | 1091.871482 | 5008.688954 | 3050.280218 | 2.197672432 |
| homeostatic | 9dpa | 374.8930257 | 92.93344377 | 233.9132347 | -2.016223032 |
| homeostatic | 9dpa | 600.3692847 | 1595.918464 | 1098.143875 | 1.410834917 |
| homeostatic | 9dpa | 97.14125879 | 5194.428814 | 2645.785036 | 5.742626098 |
| homeostatic | 9dpa | 86.44828771 | 620.4146822 | 353.431485 | 2.840796189 |
| homeostatic | 9dpa | 266.78086 | 1184.295254 | 725.5380572 | 2.151489956 |
| homeostatic | 9dpa | 40.24147109 | 327.0702011 | 183.6558361 | 3.018208089 |
| homeostatic | 9dpa | 52.66529382 | 549.7672979 | 301.2162958 | 3.377554853 |
| homeostatic | 9dpa | 62.10137664 | 572.233211 | 317.1672938 | 3.201522706 |
| homeostatic | 9dpa | 634.5085002 | 2114.763691 | 1374.636096 | 1.737656084 |
| homeostatic | 9dpa | 89.5148939 | 886.756617 | 488.1357554 | 3.307563094 |
| homeostatic | 9dpa | 53.0281771 | 484.7341622 | 268.8811697 | 3.200078831 |
| homeostatic | 9dpa | 133.8228305 | 666.3186041 | 400.0707173 | 2.320336426 |
| homeostatic | 9dpa | 111.7624887 | 1216.268834 | 664.0156612 | 3.445717409 |
| homeostatic | 9dpa | 96.68620436 | 483.1959221 | 289.9410632 | 2.322337032 |
| homeostatic | 9dpa | 141.5459778 | 1501.171758 | 821.3588681 | 3.404701591 |
| homeostatic | 9dpa | 7932.236667 | 19932.71664 | 13932.47665 | 1.329347096 |
| homeostatic | 9dpa | 309.4943467 | 714.3130429 | 511.9036948 | 1.208488544 |
| homeostatic | 9dpa | 1383.431048 | 3235.024792 | 2309.22792 | 1.226632175 |
| homeostatic | 9dpa | 37.56216982 | 276.0202924 | 156.7912311 | 2.881031032 |
| homeostatic | 9dpa | 2735.363037 | 6003.019264 | 4369.191151 | 1.133995072 |
| homeostatic | 9dpa | 36.85311759 | 337.1533035 | 187.0032105 | 3.200650974 |
| homeostatic | 9dpa | 42.66184674 | 361.6684899 | 202.1651683 | 3.084371504 |
| homeostatic | 9dpa | 326.6783998 | 1489.287003 | 907.9827016 | 2.188210058 |
| homeostatic | 9dpa | 77.03934828 | 6202.643189 | 3139.841269 | 6.329688355 |
| homeostatic | 9dpa | 119.5562506 | 536.6442069 | 328.1002288 | 2.166566334 |

| | | | | | |
|---|---|---|---|---|---|
| homeostatic | 9dpa | 244.1348721 | 1559.05629 | 901.595581 | 2.67516496 |
| homeostatic | 9dpa | 74.88393066 | 419.3063883 | 247.0951595 | 2.483579035 |
| homeostatic | 9dpa | 160.3470138 | 1303.262361 | 731.8046872 | 3.025222603 |
| homeostatic | 9dpa | 473.4312491 | 1879.669347 | 1176.550298 | 1.988439362 |
| homeostatic | 9dpa | 19.67011866 | 315.270832 | 167.4704753 | 4.006174986 |
| homeostatic | 9dpa | 144.0570559 | 1559.036902 | 851.5469788 | 3.438949092 |
| homeostatic | 9dpa | 1245.491395 | 2284.18867 | 1764.840032 | 0.874934952 |
| homeostatic | 9dpa | 479.871874 | 926.7188166 | 703.2953453 | 0.95043427 |
| homeostatic | 9dpa | 357.1870004 | 729.69383 | 543.4404152 | 1.029220534 |
| homeostatic | 9dpa | 1718.140683 | 742.224928 | 1230.182805 | -1.213200472 |
| homeostatic | 9dpa | 334.4613179 | 832.3168515 | 583.3890847 | 1.319960026 |
| homeostatic | 9dpa | 232.8204902 | 507.2435546 | 370.0320224 | 1.122790009 |
| homeostatic | 9dpa | 126.6456509 | 515.2513414 | 320.9484962 | 2.030363938 |
| homeostatic | 9dpa | 293.2293594 | 1384.654846 | 838.9421027 | 2.240881104 |
| homeostatic | 9dpa | 434.3067402 | 1513.867196 | 974.0869684 | 1.802721359 |
| homeostatic | 9dpa | 3608.127038 | 10796.76053 | 7202.443787 | 1.581564629 |
| homeostatic | 9dpa | 45.17922863 | 631.0165057 | 338.0978672 | 3.804835069 |
| homeostatic | 9dpa | 1004.447912 | 2424.45581 | 1714.451861 | 1.271851492 |
| homeostatic | 9dpa | 2761.933516 | 3651.762868 | 3206.848192 | 0.403456724 |
| homeostatic | 9dpa | 2161.834324 | 752.7948545 | 1457.314589 | -1.523749526 |
| homeostatic | 9dpa | 1146.431156 | 3938.703888 | 2542.567522 | 1.781259675 |
| homeostatic | 9dpa | 3.574513087 | 302.5555244 | 153.0650187 | 6.392472308 |
| homeostatic | 9dpa | 16.68771323 | 262.8759511 | 139.7818322 | 3.981914176 |
| homeostatic | 9dpa | 766.9456685 | 291.9636566 | 529.4546626 | -1.393058788 |
| homeostatic | 9dpa | 48.85135181 | 268.1727451 | 158.5120484 | 2.463719469 |
| homeostatic | 9dpa | 143.144404 | 413.754778 | 278.449591 | 1.531996237 |
| homeostatic | 9dpa | 232.19744 | 818.8329812 | 525.5152106 | 1.816771259 |
| homeostatic | 9dpa | 26.27717179 | 211.7155142 | 118.996343 | 3.004460735 |
| homeostatic | 9dpa | 193.5983912 | 4131.189809 | 2162.3941 | 4.416177629 |
| homeostatic | 9dpa | 1239.589611 | 2058.489118 | 1649.039365 | 0.730296109 |
| homeostatic | 9dpa | 3.106011657 | 433.2029875 | 218.1544996 | 7.124099003 |
| homeostatic | 9dpa | 163.3043971 | 453.3607022 | 308.3325496 | 1.4727406 |
| homeostatic | 9dpa | 3527.776762 | 5865.572951 | 4696.674857 | 0.733478921 |
| homeostatic | 9dpa | 60.844749 | 407.6450622 | 234.2449056 | 2.746392423 |
| homeostatic | 9dpa | 473.5690484 | 1320.851731 | 897.2103897 | 1.47947327 |
| homeostatic | 9dpa | 15.00689688 | 145.8485498 | 80.42772333 | 3.298001351 |
| homeostatic | 9dpa | 3245.30105 | 2287.526155 | 2766.413603 | -0.502618574 |
| homeostatic | 9dpa | 1316.40639 | 5158.451428 | 3237.428909 | 1.970084194 |
| homeostatic | 9dpa | 186.1398072 | 827.3688224 | 506.7543148 | 2.152471832 |
| homeostatic | 9dpa | 1.558987477 | 560.5580457 | 281.0585166 | 8.495307099 |
| homeostatic | 9dpa | 507.1115516 | 1141.565991 | 824.3387716 | 1.172921133 |
| homeostatic | 9dpa | 2288.612267 | 4336.668815 | 3312.640541 | 0.922122899 |
| homeostatic | 9dpa | 0 | 1255.935614 | 627.967807 | 12.68462699 |
| homeostatic | 9dpa | 346.4556779 | 1000.712343 | 673.5840105 | 1.530916965 |
| homeostatic | 9dpa | 246.8146422 | 605.0088185 | 425.9117303 | 1.294421406 |

| | | | | | |
|---|---|---|---|---|---|
| homeostatic | 9dpa | 477.355788 | 155.5491268 | 316.4524574 | -1.623441522 |
| homeostatic | 9dpa | 81.98670303 | 272.4703536 | 177.2285283 | 1.738763028 |
| homeostatic | 9dpa | 101.8943448 | 1455.592456 | 778.7434005 | 3.83565081 |
| homeostatic | 9dpa | 1597.044524 | 5567.692889 | 3582.368707 | 1.801276889 |
| homeostatic | 9dpa | 354.1762037 | 1833.010925 | 1093.593565 | 2.372487431 |
| homeostatic | 9dpa | 9.315847034 | 136.2810165 | 72.79843175 | 3.846266273 |
| homeostatic | 9dpa | 77.72810741 | 228.3369375 | 153.0325224 | 1.556029752 |
| homeostatic | 9dpa | 854.9132373 | 3606.116587 | 2230.514912 | 2.076455493 |
| homeostatic | 9dpa | 8.155572556 | 137.1637117 | 72.65964212 | 4.064381568 |
| homeostatic | 9dpa | 67.61947376 | 750.4319116 | 409.0256927 | 3.473100189 |
| homeostatic | 9dpa | 407.7635496 | 801.5551711 | 604.6593604 | 0.978899106 |
| homeostatic | 9dpa | 3363.257903 | 1719.735976 | 2541.496939 | -0.968243836 |
| homeostatic | 9dpa | 65.26889419 | 447.9550519 | 256.611973 | 2.782996737 |
| homeostatic | 9dpa | 100.1274472 | 658.5138718 | 379.3206595 | 2.713995704 |
| homeostatic | 9dpa | 867.2613604 | 1309.929759 | 1088.59556 | 0.596955203 |
| homeostatic | 9dpa | 142.0828847 | 1023.960809 | 583.0218468 | 2.845818918 |
| homeostatic | 9dpa | 68.5173581 | 686.115087 | 377.3162225 | 3.324661825 |
| homeostatic | 9dpa | 343.8945779 | 668.7744495 | 506.3345137 | 0.96253142 |
| homeostatic | 9dpa | 6.404967778 | 161.6016877 | 84.00332775 | 4.687156374 |
| homeostatic | 9dpa | 68.69889932 | 284.3611356 | 176.5300175 | 2.050637838 |
| homeostatic | 9dpa | 103.8001012 | 273.4359995 | 188.6180503 | 1.407850291 |
| homeostatic | 9dpa | 5.983680716 | 102.3990859 | 54.19138329 | 4.101656024 |
| homeostatic | 9dpa | 491.5881051 | 1418.250058 | 954.9190814 | 1.529066922 |
| homeostatic | 9dpa | 3298.220786 | 1782.519548 | 2540.370167 | -0.887623331 |
| homeostatic | 9dpa | 28.75737383 | 238.1370356 | 133.4472047 | 3.050320378 |
| homeostatic | 9dpa | 14.79978017 | 170.8266243 | 92.81320222 | 3.549556524 |
| homeostatic | 9dpa | 677.5176165 | 2740.05802 | 1708.787818 | 2.016114148 |
| homeostatic | 9dpa | 1106.85144 | 2729.586911 | 1918.219175 | 1.302967582 |
| homeostatic | 9dpa | 178.9554998 | 1061.153095 | 620.0542973 | 2.570432815 |
| homeostatic | 9dpa | 419.929975 | 5279.688772 | 2849.809373 | 3.652198097 |
| homeostatic | 9dpa | 727.7999805 | 1644.565851 | 1186.182916 | 1.176772267 |
| homeostatic | 9dpa | 1339.248646 | 579.012613 | 959.1306296 | -1.210060833 |
| homeostatic | 9dpa | 6.245681295 | 281.239956 | 143.7428186 | 5.497528818 |
| homeostatic | 9dpa | 96.4897916 | 476.9076107 | 286.6987011 | 2.307519656 |
| homeostatic | 9dpa | 277.7628274 | 611.1695188 | 444.4661731 | 1.14178714 |
| homeostatic | 9dpa | 6140.248027 | 24164.6979 | 15152.47296 | 1.976600432 |
| homeostatic | 9dpa | 114.8801442 | 724.5259883 | 419.7030662 | 2.660594645 |
| homeostatic | 9dpa | 223.6289581 | 643.2778423 | 433.4534002 | 1.52407497 |
| homeostatic | 9dpa | 111.7959394 | 404.6411065 | 258.218523 | 1.857097679 |
| homeostatic | 9dpa | 47.95905122 | 406.1174927 | 227.038272 | 3.089731966 |
| homeostatic | 9dpa | 124.0025221 | 377.5598084 | 250.7811653 | 1.602676594 |
| homeostatic | 9dpa | 189.502195 | 611.4950018 | 400.4985984 | 1.692070158 |
| homeostatic | 9dpa | 969.3184172 | 608.051667 | 788.6850421 | -0.670600233 |
| homeostatic | 9dpa | 429.3382793 | 206.712901 | 318.0255902 | -1.06062724 |
| homeostatic | 9dpa | 1389.010052 | 706.6448862 | 1047.827469 | -0.973653192 |

| | | | | | |
|---|---|---|---|---|---|
| homeostatic | 9dpa | 270.7522997 | 99.7255516 | 185.2389256 | -1.453228455 |
| homeostatic | 9dpa | 269.574083 | 848.905709 | 559.239896 | 1.653764331 |
| homeostatic | 9dpa | 565.9908786 | 842.9614888 | 704.4761837 | 0.575751912 |
| homeostatic | 9dpa | 9265.997316 | 13412.7945 | 11339.39591 | 0.533913068 |
| homeostatic | 9dpa | 55.46319816 | 308.5036965 | 181.9834473 | 2.478814801 |
| homeostatic | 9dpa | 7.762994186 | 926.0071795 | 466.8850868 | 6.911282285 |
| homeostatic | 9dpa | 2290.056295 | 1646.704366 | 1968.38033 | -0.475786086 |
| homeostatic | 9dpa | 0 | 363.4455811 | 181.7227906 | 10.89683745 |
| homeostatic | 9dpa | 385.8637826 | 1316.303977 | 851.0838799 | 1.771736234 |
| homeostatic | 9dpa | 1491.043544 | 906.423165 | 1198.733354 | -0.72091864 |
| homeostatic | 9dpa | 2.306376703 | 157.89079 | 80.09858334 | 6.089823953 |
| homeostatic | 9dpa | 82.27023263 | 266.8204841 | 174.5453584 | 1.699007097 |
| homeostatic | 9dpa | 12.45181248 | 132.9449999 | 72.69840619 | 3.415330035 |
| homeostatic | 9dpa | 312.8964507 | 1542.226445 | 927.5614478 | 2.301742426 |
| homeostatic | 9dpa | 575.7459015 | 1680.532643 | 1128.139272 | 1.544769494 |
| homeostatic | 9dpa | 2784.965005 | 1947.493565 | 2366.229285 | -0.516764351 |
| homeostatic | 9dpa | 26.64378028 | 114.873094 | 70.75843714 | 2.112459449 |
| homeostatic | 9dpa | 1.300709699 | 250.0200228 | 125.6603663 | 7.596347377 |
| homeostatic | 9dpa | 857.5071887 | 1352.203364 | 1104.855277 | 0.658641549 |
| homeostatic | 9dpa | 49.79443348 | 187.7676796 | 118.7810566 | 1.921941905 |
| homeostatic | 9dpa | 8.626467212 | 154.5876815 | 81.60707438 | 4.172125262 |
| homeostatic | 9dpa | 86.9343734 | 256.3982855 | 171.6663294 | 1.557431011 |
| homeostatic | 9dpa | 146.8128771 | 711.7018154 | 429.2573463 | 2.278720044 |
| homeostatic | 9dpa | 105.2576899 | 287.5183032 | 196.3879965 | 1.457104315 |
| homeostatic | 9dpa | 1228.312289 | 4699.361897 | 2963.837093 | 1.936019842 |
| homeostatic | 9dpa | 109.0270694 | 671.1834428 | 390.1052561 | 2.625723258 |
| homeostatic | 9dpa | 211.5443995 | 452.534832 | 332.0396157 | 1.09940323 |
| homeostatic | 9dpa | 458.8997865 | 1624.987942 | 1041.943864 | 1.824874275 |
| homeostatic | 9dpa | 438.0175184 | 235.4286123 | 336.7230653 | -0.899226049 |
| homeostatic | 9dpa | 66.82055776 | 290.5459969 | 178.6832773 | 2.12868196 |
| homeostatic | 9dpa | 738.8479027 | 1994.170229 | 1366.509066 | 1.431825246 |
| homeostatic | 9dpa | 232.2117378 | 464.4690192 | 348.3403785 | 1.007351376 |
| homeostatic | 9dpa | 178.6360311 | 584.7415287 | 381.6887799 | 1.714837358 |
| homeostatic | 9dpa | 158.4781373 | 404.4098459 | 281.4439916 | 1.354001469 |
| homeostatic | 9dpa | 16176.98122 | 22024.7612 | 19100.87121 | 0.445265723 |
| homeostatic | 9dpa | 637.9006117 | 253.8734466 | 445.8870291 | -1.336142386 |
| homeostatic | 9dpa | 125.9840065 | 357.8726142 | 241.9283103 | 1.508235524 |
| homeostatic | 9dpa | 44.87301994 | 219.2145177 | 132.0437688 | 2.27653975 |
| homeostatic | 9dpa | 174.8099769 | 623.7157116 | 399.2628443 | 1.836883537 |
| homeostatic | 9dpa | 282.8427288 | 689.5235996 | 486.1831642 | 1.283812624 |
| homeostatic | 9dpa | 9062.464119 | 18083.31017 | 13572.88715 | 0.996806001 |
| homeostatic | 9dpa | 55.8415789 | 226.2453963 | 141.0434876 | 2.026056379 |
| homeostatic | 9dpa | 114.3882753 | 306.5060282 | 210.4471517 | 1.425241126 |
| homeostatic | 9dpa | 1628.513976 | 2413.822011 | 2021.167993 | 0.568920691 |
| homeostatic | 9dpa | 96.85948407 | 244.2944162 | 170.5769501 | 1.339853227 |

| | | | | | |
|---|---|---|---|---|---|
| homeostatic | 9dpa | 5898.476623 | 8894.466572 | 7396.471597 | 0.592847776 |
| homeostatic | 9dpa | 359.2540784 | 819.7719834 | 589.5130309 | 1.191847257 |
| homeostatic | 9dpa | 25.80492896 | 345.3620178 | 185.5834734 | 3.740374164 |
| homeostatic | 9dpa | 5291.395988 | 12283.1521 | 8787.274044 | 1.215082027 |
| homeostatic | 9dpa | 22.37238595 | 122.5304576 | 72.45142179 | 2.447356707 |
| homeostatic | 9dpa | 0 | 256.4854699 | 128.2427349 | 10.39088132 |
| homeostatic | 9dpa | 214.8032203 | 617.3993609 | 416.1012906 | 1.521880501 |
| homeostatic | 9dpa | 768.5661299 | 1651.319483 | 1209.942806 | 1.104815236 |
| homeostatic | 9dpa | 9629.940376 | 14480.30449 | 12055.12243 | 0.588732607 |
| homeostatic | 9dpa | 0 | 166.2833029 | 83.14165145 | 9.767929292 |
| homeostatic | 9dpa | 103.2810359 | 225.3824019 | 164.3317189 | 1.125189522 |
| homeostatic | 9dpa | 148.8703011 | 314.4580314 | 231.6641663 | 1.083321305 |
| homeostatic | 9dpa | 441.8691471 | 647.2403829 | 544.554765 | 0.55539969 |
| homeostatic | 9dpa | 10.89808266 | 246.9523032 | 128.9251929 | 4.49591088 |
| homeostatic | 9dpa | 11.53562492 | 78.06874317 | 44.80218405 | 2.766577429 |
| homeostatic | 9dpa | 614.4182006 | 389.2299885 | 501.8240945 | -0.65802905 |
| homeostatic | 9dpa | 0.8144999 | 194.8961179 | 97.8553089 | 7.968010989 |
| homeostatic | 9dpa | 301.11303 | 167.8027534 | 234.4578917 | -0.844554783 |
| homeostatic | 9dpa | 3078.267769 | 1535.445129 | 2306.856449 | -1.004807727 |
| homeostatic | 9dpa | 2123.225364 | 648.8044293 | 1386.014896 | -1.712265993 |
| homeostatic | 9dpa | 359.9695552 | 655.1633307 | 507.5664429 | 0.867201632 |
| homeostatic | 9dpa | 68.23410209 | 251.1063743 | 159.6702382 | 1.876070959 |
| homeostatic | 9dpa | 683.29113 | 1041.740974 | 862.5160519 | 0.611677133 |
| homeostatic | 9dpa | 49.70790207 | 773.9737032 | 411.8408027 | 3.959196205 |
| homeostatic | 9dpa | 458.4818325 | 688.5980665 | 573.5399495 | 0.582837237 |
| homeostatic | 9dpa | 3449.736356 | 4511.687469 | 3980.711913 | 0.387619411 |
| homeostatic | 9dpa | 859.2307777 | 1162.426714 | 1010.828746 | 0.435868731 |
| homeostatic | 9dpa | 136.7155952 | 372.1868577 | 254.4512265 | 1.450309296 |
| homeostatic | 9dpa | 6585.566415 | 11735.7056 | 9160.636006 | 0.833482203 |
| homeostatic | 9dpa | 571.0771846 | 1208.472037 | 889.7746108 | 1.081499678 |
| homeostatic | 9dpa | 405.0831897 | 795.8874393 | 600.4853145 | 0.976553783 |
| homeostatic | 9dpa | 417.4196495 | 849.7780456 | 633.5988476 | 1.028189038 |
| homeostatic | 9dpa | 1036.308558 | 1516.445121 | 1276.376839 | 0.550019563 |
| homeostatic | 9dpa | 15.1765932 | 137.1273889 | 76.15199105 | 3.190401358 |
| homeostatic | 9dpa | 440.9826814 | 894.4687116 | 667.7256965 | 1.019956356 |
| homeostatic | 9dpa | 235.4565698 | 493.503879 | 364.4802244 | 1.064945452 |
| homeostatic | 9dpa | 638.0449293 | 398.5863834 | 518.3156564 | -0.682179378 |
| homeostatic | 9dpa | 1806.726735 | 4117.76056 | 2962.243648 | 1.188088314 |
| homeostatic | 9dpa | 733.7219319 | 1835.362259 | 1284.542096 | 1.323486313 |
| homeostatic | 9dpa | 125.6307958 | 0 | 62.81539789 | -9.504434324 |
| homeostatic | 9dpa | 48.05121084 | 165.8516525 | 106.9514317 | 1.79333001 |
| homeostatic | 9dpa | 195.6685108 | 594.0454326 | 394.8569717 | 1.600191683 |
| homeostatic | 9dpa | 2146.849775 | 6257.967547 | 4202.408661 | 1.543587377 |
| homeostatic | 9dpa | 399.5296889 | 165.3301729 | 282.4299309 | -1.26652986 |
| homeostatic | 9dpa | 349.3013007 | 105.4384034 | 227.3698521 | -1.730768334 |

| | | | | | |
|---|---|---|---|---|---|
| homeostatic | 9dpa | 3.886853576 | 60.6741852 | 32.28051939 | 3.972944195 |
| homeostatic | 9dpa | 79.29001514 | 204.1097664 | 141.6998907 | 1.366443491 |
| homeostatic | 9dpa | 0 | 161.6218448 | 80.8109224 | 9.725844356 |
| homeostatic | 9dpa | 32.44243093 | 157.9746633 | 95.20854713 | 2.280430456 |
| homeostatic | 9dpa | 411.2553127 | 265.0437936 | 338.1495531 | -0.636669697 |
| homeostatic | 9dpa | 3262.437989 | 1794.21287 | 2528.325429 | -0.863070537 |
| homeostatic | 9dpa | 7.078153078 | 96.37100094 | 51.72457701 | 3.778597023 |
| homeostatic | 9dpa | 64.42877152 | 10.35077087 | 37.3897712 | -2.619433584 |
| homeostatic | 9dpa | 10.97876833 | 98.21010451 | 54.59443642 | 3.148033606 |
| homeostatic | 9dpa | 711.1190817 | 1097.793059 | 904.4560704 | 0.627873206 |
| homeostatic | 9dpa | 1208.117626 | 2389.256061 | 1798.686843 | 0.984107658 |
| homeostatic | 9dpa | 201.94333 | 360.4665123 | 281.2049212 | 0.835415153 |
| homeostatic | 9dpa | 3016.562293 | 1585.381963 | 2300.972128 | -0.928702411 |
| homeostatic | 9dpa | 454.0548752 | 872.0661989 | 663.060537 | 0.943902364 |
| homeostatic | 9dpa | 193.1850517 | 364.3819936 | 278.7835226 | 0.918021133 |
| homeostatic | 9dpa | 246.7535038 | 437.8853685 | 342.3194361 | 0.826502706 |
| homeostatic | 9dpa | 424.2096746 | 252.1941669 | 338.2019208 | -0.754154561 |
| homeostatic | 9dpa | 192.7569875 | 47.32296575 | 120.0399766 | -2.026277986 |
| homeostatic | 9dpa | 3609.227633 | 5438.329191 | 4523.778412 | 0.591254193 |
| homeostatic | 9dpa | 10166.75498 | 18099.85829 | 14133.30663 | 0.832263874 |
| homeostatic | 9dpa | 36.16326372 | 200.6320052 | 118.3976345 | 2.476452767 |
| homeostatic | 9dpa | 596.6468588 | 360.8426467 | 478.7447528 | -0.732461587 |
| homeostatic | 9dpa | 91.6432307 | 219.815289 | 155.7292599 | 1.254977539 |
| homeostatic | 9dpa | 253.080662 | 932.8086879 | 592.9446749 | 1.88248629 |
| homeostatic | 9dpa | 66.35814851 | 0 | 33.17907426 | -8.58100048 |
| homeostatic | 9dpa | 2449.453088 | 3655.836532 | 3052.64481 | 0.578422116 |
| homeostatic | 9dpa | 254.6991932 | 493.1668907 | 373.9330419 | 0.955675097 |
| homeostatic | 9dpa | 0 | 87.15458771 | 43.57729386 | 8.8363025 |
| homeostatic | 9dpa | 0 | 99.40991728 | 49.70495864 | 9.02715517 |
| homeostatic | 9dpa | 272.5265989 | 121.1135083 | 196.8200536 | -1.172063475 |
| homeostatic | 9dpa | 39.47788493 | 289.8536156 | 164.6657503 | 2.884030008 |
| homeostatic | 9dpa | 156.2769286 | 267.9697215 | 212.123325 | 0.781566473 |
| homeostatic | 9dpa | 2311.140584 | 4171.535087 | 3241.337835 | 0.852369138 |
| homeostatic | 9dpa | 121.8035561 | 0 | 60.90177803 | -9.458839939 |
| homeostatic | 9dpa | 134.891618 | 1478.8278 | 806.8597088 | 3.456344488 |
| homeostatic | 9dpa | 185.3850105 | 75.54034703 | 130.4626788 | -1.301631006 |
| homeostatic | 9dpa | 302.8817369 | 633.9307556 | 468.4062462 | 1.069176215 |
| homeostatic | 9dpa | 0 | 106.089497 | 53.04474852 | 9.115139194 |
| homeostatic | 9dpa | 17.24896671 | 260.7697002 | 139.0093335 | 3.928423074 |
| homeostatic | 9dpa | 33.60131761 | 244.7757466 | 139.1885321 | 2.866149451 |
| homeostatic | 9dpa | 180.8541229 | 497.7957395 | 339.3249312 | 1.465895233 |
| homeostatic | 9dpa | 967.3052626 | 484.5265115 | 725.915887 | -1.001975725 |
| homeostatic | 9dpa | 2.62399346 | 162.4554553 | 82.53972437 | 5.964669727 |
| homeostatic | 9dpa | 562.113735 | 775.8265316 | 668.9701333 | 0.466639406 |
| homeostatic | 9dpa | 427.3510566 | 943.5376129 | 685.4443348 | 1.144083481 |

| | | | | | |
|---|---|---|---|---|---|
| homeostatic | 9dpa | 0 | 76.57812168 | 38.28906084 | 8.645008393 |
| homeostatic | 9dpa | 6.286861708 | 1273.318489 | 639.8026754 | 7.674875433 |
| homeostatic | 9dpa | 549.9457383 | 1018.493493 | 784.2196155 | 0.890143172 |
| homeostatic | 9dpa | 10.71846828 | 92.88655771 | 51.80251299 | 3.099931875 |
| homeostatic | 9dpa | 3878.24717 | 5327.453253 | 4602.850211 | 0.458987199 |
| homeostatic | 9dpa | 19.33528335 | 159.1938959 | 89.26458961 | 3.031066347 |
| homeostatic | 9dpa | 10.18173189 | 179.6629732 | 94.92235253 | 4.148825884 |
| homeostatic | 9dpa | 0 | 97.72086007 | 48.86043003 | 8.996930554 |
| homeostatic | 9dpa | 3221.585606 | 5756.898001 | 4489.241804 | 0.837646086 |
| homeostatic | 9dpa | 187.4559837 | 532.0254614 | 359.7407226 | 1.509743014 |
| homeostatic | 9dpa | 4561.541643 | 5921.877437 | 5241.70954 | 0.376962678 |
| homeostatic | 9dpa | 118.943468 | 286.7943179 | 202.8688929 | 1.276017008 |
| homeostatic | 9dpa | 1132.316682 | 750.67988 | 941.4982808 | -0.592887807 |
| homeostatic | 9dpa | 774.391218 | 1136.125274 | 955.258246 | 0.555146563 |
| homeostatic | 9dpa | 83.55287678 | 0 | 41.77643839 | -8.914035055 |
| homeostatic | 9dpa | 668.1669868 | 1467.363521 | 1067.765254 | 1.135266591 |
| homeostatic | 9dpa | 1083.513483 | 1384.150091 | 1233.831787 | 0.35203905 |
| homeostatic | 9dpa | 0 | 118.7547408 | 59.37737039 | 9.279425266 |
| homeostatic | 9dpa | 80.91343359 | 24.19345619 | 52.55344489 | -1.727903783 |
| homeostatic | 9dpa | 123.1704279 | 369.0037857 | 246.0871068 | 1.582872298 |
| homeostatic | 9dpa | 9.373200952 | 164.2657437 | 86.81947235 | 4.151144229 |
| homeostatic | 9dpa | 120.969533 | 0 | 60.4847665 | -9.448299574 |
| homeostatic | 9dpa | 0 | 186.7151376 | 93.35756879 | 9.933367907 |
| homeostatic | 9dpa | 579.8258871 | 938.2029974 | 759.0144423 | 0.695818096 |
| homeostatic | 9dpa | 1808.000241 | 1323.691701 | 1565.845971 | -0.450916853 |
| homeostatic | 9dpa | 0 | 199.7546431 | 99.87732157 | 10.03054143 |
| homeostatic | 9dpa | 44.77877306 | 224.485032 | 134.6319025 | 2.332031858 |
| homeostatic | 9dpa | 869.509667 | 479.4053835 | 674.4575253 | -0.857029425 |
| homeostatic | 9dpa | 273.3438735 | 676.2827166 | 474.813295 | 1.306135586 |
| homeostatic | 9dpa | 0 | 62.40715742 | 31.20357871 | 8.358667736 |
| homeostatic | 9dpa | 560.6985746 | 386.1120546 | 473.4053146 | -0.541089224 |
| homeostatic | 9dpa | 352.8543904 | 917.5550583 | 635.2047243 | 1.377092591 |
| homeostatic | 9dpa | 0 | 70.24025744 | 35.12012872 | 8.522996558 |
| homeostatic | 9dpa | 66.03971737 | 225.3444372 | 145.6920773 | 1.770043046 |
| homeostatic | 9dpa | 0 | 91.1847477 | 45.59237385 | 8.904551408 |
| homeostatic | 9dpa | 53.08768415 | 134.4020578 | 93.74487099 | 1.347907389 |
| homeostatic | 9dpa | 255.6914741 | 115.7610175 | 185.7262458 | -1.151729292 |
| homeostatic | 9dpa | 257.9496163 | 129.117857 | 193.5337366 | -0.995977578 |
| homeostatic | 9dpa | 2.448775969 | 457.3570779 | 229.9029269 | 7.57136502 |
| homeostatic | 9dpa | 1296.358255 | 1923.818955 | 1610.088605 | 0.571702585 |
| homeostatic | 9dpa | 2008.31737 | 1256.642013 | 1632.479691 | -0.678305048 |
| homeostatic | 9dpa | 478.9712198 | 278.2497116 | 378.6104657 | -0.783198863 |
| homeostatic | 9dpa | 525.4377157 | 339.4875462 | 432.462631 | -0.628977841 |
| homeostatic | 9dpa | 78.75923346 | 300.8641655 | 189.8116995 | 1.935565228 |
| homeostatic | 9dpa | 16.67000728 | 153.1584711 | 84.91423921 | 3.185855868 |

| | | | | | |
|---|---|---|---|---|---|
| homeostatic | 9dpa | 323.7401671 | 165.8909129 | 244.81554 | -0.970042177 |
| homeostatic | 9dpa | 469.8864022 | 986.7184325 | 728.3024173 | 1.070849316 |
| homeostatic | 9dpa | 458.1751644 | 778.1044636 | 618.139814 | 0.767233566 |
| homeostatic | 9dpa | 664.1588572 | 995.6800632 | 829.9194602 | 0.584308073 |
| homeostatic | 9dpa | 1056.555698 | 1456.283244 | 1256.419471 | 0.461583419 |
| homeostatic | 9dpa | 119.4868544 | 0 | 59.7434272 | -9.432521093 |
| homeostatic | 9dpa | 523.3634274 | 346.9818614 | 435.1726444 | -0.599060218 |
| homeostatic | 9dpa | 4.355560294 | 124.8502992 | 64.60292977 | 4.839493101 |
| homeostatic | 9dpa | 54.81062287 | 156.8655101 | 105.8380665 | 1.527014059 |
| homeostatic | 9dpa | 0 | 77.88336409 | 38.94168205 | 8.677572412 |
| homeostatic | 9dpa | 859.9221617 | 1383.119239 | 1121.5207 | 0.684868221 |
| homeostatic | 9dpa | 0 | 142.7258142 | 71.36290708 | 23.9297349 |
| homeostatic | 9dpa | 111.237067 | 1574.014521 | 842.6257938 | 3.819794389 |
| homeostatic | 9dpa | 534.6239013 | 1041.560965 | 788.0924329 | 0.962247254 |
| homeostatic | 9dpa | 24.52763307 | 123.8310138 | 74.17932343 | 2.340377964 |
| homeostatic | 9dpa | 691.3326713 | 1349.2726 | 1020.302636 | 0.965497353 |
| homeostatic | 9dpa | 0 | 74.2327098 | 37.1163549 | 8.600379172 |
| homeostatic | 9dpa | 459.7631647 | 208.2600039 | 334.0115843 | -1.141772034 |
| homeostatic | 9dpa | 66.92077272 | 0 | 33.46038636 | -8.596361202 |
| homeostatic | 9dpa | 304.3319545 | 86.83897363 | 195.5854641 | -1.810626525 |
| homeostatic | 9dpa | 1762.18259 | 1248.387637 | 1505.285114 | -0.498451031 |
| homeostatic | 9dpa | 401.3105386 | 1157.718217 | 779.514378 | 1.529925905 |
| homeostatic | 9dpa | 57.14055852 | 0 | 28.57027926 | -8.367654572 |
| homeostatic | 9dpa | 147.0489436 | 485.3522763 | 316.2006099 | 1.725597693 |
| homeostatic | 9dpa | 687.1205337 | 1352.604395 | 1019.862464 | 0.978521964 |
| homeostatic | 9dpa | 0 | 66.84244075 | 33.42122038 | 8.452781781 |
| homeostatic | 9dpa | 1766.126116 | 2858.803525 | 2312.464821 | 0.695505937 |
| homeostatic | 9dpa | 44.2374369 | 0 | 22.11871845 | -7.996266947 |
| homeostatic | 9dpa | 122.487971 | 361.9976288 | 242.2427999 | 1.563042259 |
| homeostatic | 9dpa | 12.55008571 | 138.4335015 | 75.49179361 | 3.473245364 |
| homeostatic | 9dpa | 10534.75529 | 13799.60753 | 12167.18141 | 0.389708586 |
| homeostatic | 9dpa | 65.56580461 | 331.4979565 | 198.5318806 | 2.335810302 |
| homeostatic | 9dpa | 425.4106769 | 288.2233328 | 356.8170049 | -0.563265874 |
| homeostatic | 9dpa | 74930.95233 | 101995.5557 | 88463.25399 | 0.444897336 |
| homeostatic | 9dpa | 4.475854301 | 47.0470486 | 25.76145145 | 3.4135398 |
| homeostatic | 9dpa | 5594.30343 | 11256.12564 | 8425.214535 | 1.008682271 |
| homeostatic | 9dpa | 0 | 53.25465877 | 26.62732939 | 8.120566064 |
| homeostatic | 9dpa | 890.7301313 | 513.7790523 | 702.2545918 | -0.795268368 |
| homeostatic | 9dpa | 366.3575603 | 1499.709758 | 933.0336593 | 2.034000312 |
| homeostatic | 9dpa | 381.4558357 | 643.0163036 | 512.2360697 | 0.752034257 |
| homeostatic | 9dpa | 4182.645331 | 2767.186296 | 3474.915814 | -0.59659797 |
| homeostatic | 9dpa | 368.5673582 | 619.9206602 | 494.2440092 | 0.753327602 |
| homeostatic | 9dpa | 527.2470384 | 318.4028162 | 422.8249273 | -0.729956447 |
| homeostatic | 9dpa | 380.9646267 | 853.6161415 | 617.2903841 | 1.165136019 |
| homeostatic | 9dpa | 0 | 143.4637379 | 71.73186895 | 23.93791489 |

| | | | | | |
|---|---|---|---|---|---|
| homeostatic | 9dpa | 9910.411853 | 16541.25872 | 13225.83529 | 0.739203859 |
| homeostatic | 9dpa | 17.07070051 | 166.4080375 | 91.73936898 | 3.293927773 |
| homeostatic | 9dpa | 0 | 234.6292651 | 117.3146326 | 24.60715971 |
| homeostatic | 9dpa | 0 | 232.9845539 | 116.492277 | 24.5977762 |
| homeostatic | 9dpa | 582.9335769 | 376.8607753 | 479.8971761 | -0.630586107 |
| homeostatic | 9dpa | 0 | 419.5806837 | 209.7903419 | 24.55833994 |
| homeostatic | 9dpa | 0 | 419.5806837 | 209.7903419 | 24.55833994 |
| homeostatic | 9dpa | 0 | 133.940534 | 66.97026699 | 9.455507544 |
| homeostatic | 9dpa | 1146.022628 | 1612.671025 | 1379.346827 | 0.492515623 |
| homeostatic | 9dpa | 1053.051528 | 571.9244143 | 812.4879711 | -0.878233718 |
| homeostatic | 9dpa | 167.4112603 | 601.7648201 | 384.5880402 | 1.846160838 |
| homeostatic | 9dpa | 167.4112603 | 601.7648201 | 384.5880402 | 1.846160838 |
| homeostatic | 9dpa | 932.1818998 | 1798.868508 | 1365.525204 | 0.948975146 |
| homeostatic | 9dpa | 1073.850207 | 629.3786209 | 851.6144138 | -0.772932523 |
| homeostatic | 9dpa | 457.3546412 | 1080.911435 | 769.1330381 | 1.241792741 |
| homeostatic | 9dpa | 614.3724557 | 1234.754054 | 924.563255 | 1.009113666 |
| homeostatic | 9dpa | 2003.553981 | 3685.394297 | 2844.474139 | 0.878923604 |
| homeostatic | 9dpa | 438.2239623 | 252.0007393 | 345.1123508 | -0.79332406 |
| homeostatic | 9dpa | 1532.188374 | 769.5736782 | 1150.881026 | -0.99264958 |
| homeostatic | 9dpa | 707.6059215 | 995.2888417 | 851.4473816 | 0.493952931 |
| homeostatic | 9dpa | 583.7746459 | 790.6199741 | 687.19731 | 0.434856055 |
| homeostatic | 9dpa | 0 | 117.3693515 | 58.68467574 | 23.66489505 |
| homeostatic | 9dpa | 1913.818916 | 2493.284389 | 2203.551652 | 0.382761072 |
| homeostatic | 9dpa | 247.8434385 | 637.4317642 | 442.6376014 | 1.363705608 |
| homeostatic | 9dpa | 660.1515299 | 478.7209802 | 569.4362551 | -0.462838661 |
| homeostatic | 9dpa | 0.762664748 | 68.3129963 | 34.53783052 | 6.470259638 |
| homeostatic | 9dpa | 320.1942462 | 469.8545013 | 395.0243738 | 0.55516516 |
| homeostatic | 9dpa | 635.6116943 | 368.0429732 | 501.8273338 | -0.795372864 |
| homeostatic | 9dpa | 132.3301233 | 0 | 66.16506167 | -23.26543951 |
| homeostatic | 9dpa | 0 | 156.1072951 | 78.05364754 | 9.676462726 |
| homeostatic | 9dpa | 1522.337856 | 2604.523809 | 2063.430833 | 0.775569616 |
| homeostatic | 9dpa | 0 | 109.8925547 | 54.94627733 | 9.171930155 |
| homeostatic | 9dpa | 3486.397712 | 2686.0059 | 3086.201806 | -0.375506847 |
| homeostatic | 9dpa | 136.1743687 | 0 | 68.08718433 | -9.619598452 |
| homeostatic | 9dpa | 302.9562875 | 850.6995651 | 576.8279263 | 1.488513195 |
| homeostatic | 9dpa | 9449.864349 | 14374.72711 | 11912.29573 | 0.605324544 |
| homeostatic | 9dpa | 2657.782134 | 4583.330606 | 3620.55637 | 0.786925668 |
| homeostatic | 9dpa | 212.0568694 | 401.0920759 | 306.5744726 | 0.920527566 |
| homeostatic | 9dpa | 205.9022123 | 62.83998527 | 134.3710988 | -1.719720733 |
| homeostatic | 9dpa | 140.3983182 | 242.2924251 | 191.3453717 | 0.792229887 |
| homeostatic | 9dpa | 3599.616854 | 7138.821876 | 5369.219365 | 0.988171336 |
| homeostatic | 9dpa | 0 | 70.06315542 | 35.03157771 | 8.522496563 |
| homeostatic | 9dpa | 554.0865056 | 360.472701 | 457.2796033 | -0.626859848 |
| homeostatic | 9dpa | 88.1143389 | 181.3757991 | 134.745069 | 1.035092774 |
| homeostatic | 9dpa | 52.33822538 | 238.0849878 | 145.2116066 | 2.187315674 |

| | | | | | |
|---|---|---|---|---|---|
| homeostatic | 9dpa | 616.5782158 | 259.3991716 | 437.9886937 | -1.247549978 |
| homeostatic | 9dpa | 112.5740267 | 0 | 56.28701336 | -23.04473399 |
| homeostatic | 9dpa | 313.0025072 | 506.9524109 | 409.977459 | 0.697391986 |
| homeostatic | 9dpa | 0 | 98.25326357 | 49.12663179 | 9.009163605 |
| homeostatic | 9dpa | 2510.797175 | 3801.388354 | 3156.092764 | 0.598256882 |
| homeostatic | 9dpa | 33.42953121 | 137.9288473 | 85.67918924 | 2.038466171 |
| homeostatic | 9dpa | 184.5811205 | 78.43993912 | 131.5105298 | -1.243062757 |
| homeostatic | 9dpa | 354.337371 | 881.0968099 | 617.7170905 | 1.315302111 |
| homeostatic | 9dpa | 3264.492272 | 2142.373834 | 2703.433053 | -0.60817929 |
| homeostatic | 9dpa | 423.1552087 | 598.7805735 | 510.9678911 | 0.504550692 |
| homeostatic | 9dpa | 9.158580408 | 94.16133651 | 51.65995846 | 3.382757782 |
| homeostatic | 9dpa | 278.9079739 | 627.753295 | 453.3306344 | 1.171670379 |
| homeostatic | 9dpa | 183.9194463 | 536.2230697 | 360.071258 | 1.546074981 |
| homeostatic | 9dpa | 202.6898886 | 0 | 101.3449443 | -23.44872698 |
| homeostatic | 9dpa | 100.2221169 | 258.5843591 | 179.403238 | 1.365799568 |
| homeostatic | 9dpa | 3623.52516 | 5414.267971 | 4518.896566 | 0.579579324 |
| homeostatic | 9dpa | 6.298640735 | 61.82825063 | 34.06344568 | 3.28093313 |
| homeostatic | 9dpa | 648.9768128 | 327.0791231 | 488.0279679 | -0.987654239 |
| homeostatic | 9dpa | 408.2114845 | 231.9814877 | 320.0964861 | -0.81689213 |
| homeostatic | 9dpa | 662.5059425 | 927.9148504 | 795.2103965 | 0.488022705 |
| homeostatic | 9dpa | 0 | 94.77501715 | 47.38750858 | 8.957204748 |
| homeostatic | 9dpa | 33.81182338 | 0 | 16.90591169 | -7.608829369 |
| homeostatic | 9dpa | 0 | 65.74574861 | 32.87287431 | 8.424334211 |
| homeostatic | 9dpa | 714.7784766 | 960.3082336 | 837.5433551 | 0.425103409 |
| homeostatic | 9dpa | 147.390779 | 539.3062801 | 343.3485295 | 1.873574729 |
| homeostatic | 9dpa | 229.1280129 | 343.6781001 | 286.4030565 | 0.587222507 |
| homeostatic | 9dpa | 14.1173347 | 71.76538626 | 42.94136048 | 2.335838626 |
| homeostatic | 9dpa | 4780.418972 | 10536.99556 | 7658.707265 | 1.14030251 |
| homeostatic | 9dpa | 608.8714195 | 965.2634678 | 787.0674437 | 0.666010416 |
| homeostatic | 9dpa | 293.2293951 | 570.6965823 | 431.9629887 | 0.962694716 |
| homeostatic | 9dpa | 2388.094399 | 1341.874878 | 1864.984638 | -0.832322731 |
| homeostatic | 9dpa | 39.45020509 | 240.8534289 | 140.151817 | 2.610046649 |
| homeostatic | 9dpa | 3.99052388 | 62.37671153 | 33.1836177 | 3.987652734 |
| homeostatic | 9dpa | 550.0246346 | 935.6852243 | 742.8549294 | 0.76635726 |
| homeostatic | 9dpa | 4336.609025 | 2669.467614 | 3503.03832 | -0.700472085 |
| homeostatic | 9dpa | 0 | 118.1474325 | 59.07371623 | 9.276057189 |
| homeostatic | 9dpa | 0 | 55.9112572 | 27.9556286 | 8.191496293 |
| homeostatic | 9dpa | 508.5990841 | 279.9716191 | 394.2853516 | -0.856731634 |
| homeostatic | 9dpa | 4513.690447 | 5876.446538 | 5195.068492 | 0.381250392 |
| homeostatic | 9dpa | 496.3227044 | 936.2493498 | 716.2860271 | 0.917700309 |
| homeostatic | 9dpa | 3988.211928 | 6058.833053 | 5023.52249 | 0.603234283 |
| homeostatic | 9dpa | 6428.285272 | 8327.879895 | 7378.082584 | 0.374196909 |
| homeostatic | 9dpa | 66.65388631 | 159.4227708 | 113.0383286 | 1.248994905 |
| homeostatic | 9dpa | 88.25647223 | 381.0294635 | 234.6429679 | 2.11292041 |
| homeostatic | 9dpa | 12.58531576 | 159.8832266 | 86.23427118 | 3.68113642 |

| | | | | | |
|---|---|---|---|---|---|
| homeostatic | 9dpa | 48.98324298 | 0 | 24.49162149 | -8.146543961 |
| homeostatic | 9dpa | 357.0034349 | 715.3523763 | 536.1779056 | 1.005420573 |
| homeostatic | 9dpa | 2002.855723 | 2707.976906 | 2355.416314 | 0.437134986 |
| homeostatic | 9dpa | 11.99815739 | 134.1883319 | 73.09324467 | 3.477199963 |
| homeostatic | 9dpa | 20.22570631 | 65.98777668 | 43.1067415 | 1.698162016 |
| homeostatic | 9dpa | 584.644855 | 872.4947484 | 728.5698017 | 0.581504464 |
| homeostatic | 9dpa | 11878.46042 | 14152.20397 | 13015.33219 | 0.2526919 |
| homeostatic | 9dpa | 144.2389767 | 24.85831324 | 84.54864495 | -2.523545331 |
| homeostatic | 9dpa | 100.0657835 | 839.4221224 | 469.7439529 | 3.071315822 |
| homeostatic | 9dpa | 67.52160022 | 0 | 33.76080011 | -8.609835266 |
| homeostatic | 9dpa | 10.53766703 | 83.91912691 | 47.22839697 | 3.009219436 |
| homeostatic | 9dpa | 61.89859576 | 379.4894544 | 220.6940251 | 2.613308227 |
| homeostatic | 9dpa | 1181.374459 | 770.1627967 | 975.7686277 | -0.616005463 |
| homeostatic | 9dpa | 0 | 42.47061064 | 21.23530532 | 7.797290133 |
| homeostatic | 9dpa | 1839.095425 | 2790.038169 | 2314.566797 | 0.601815187 |
| homeostatic | 9dpa | 70.37115867 | 0 | 35.18557934 | -8.667345184 |
| homeostatic | 9dpa | 54.94616944 | 134.1456818 | 94.54592564 | 1.281923826 |
| homeostatic | 9dpa | 0.519662492 | 77.14450223 | 38.83208236 | 7.21767232 |
| homeostatic | 9dpa | 471.8253793 | 655.7663356 | 563.7958574 | 0.476266462 |
| homeostatic | 9dpa | 1053.532352 | 386.7130802 | 720.1227159 | -1.447036322 |
| homeostatic | 9dpa | 3405.877807 | 5956.821436 | 4681.349621 | 0.806712176 |
| homeostatic | 9dpa | 0 | 70.69854676 | 35.34927338 | 8.531686657 |
| homeostatic | 9dpa | 235.0146801 | 458.5312935 | 346.7729868 | 0.967231438 |
| homeostatic | 9dpa | 624.608899 | 1157.572885 | 891.0908918 | 0.889291385 |
| homeostatic | 9dpa | 11552.51366 | 19719.1082 | 15635.81093 | 0.77148572 |
| homeostatic | 9dpa | 970.5167696 | 1402.562021 | 1186.539395 | 0.531174946 |
| homeostatic | 9dpa | 89.42627281 | 179.362721 | 134.3944969 | 1.014719879 |
| homeostatic | 9dpa | 5.240483093 | 77.16127254 | 41.20087781 | 3.893919616 |
| homeostatic | 9dpa | 1034.886814 | 783.3530558 | 909.1199351 | -0.401162767 |
| homeostatic | 9dpa | 30.26058382 | 127.3022802 | 78.78143199 | 2.067749263 |
| homeostatic | 9dpa | 46.03291952 | 0 | 23.01645976 | -8.054174969 |
| homeostatic | 9dpa | 0 | 77.91536258 | 38.95768129 | 8.67713417 |
| homeostatic | 9dpa | 1229.718332 | 1905.897696 | 1567.808014 | 0.631599035 |
| homeostatic | 9dpa | 181.4087066 | 506.7300974 | 344.069402 | 1.481931878 |
| homeostatic | 9dpa | 53177.14927 | 82250.77503 | 67713.96215 | 0.629245953 |
| homeostatic | 9dpa | 917.0265855 | 1897.489645 | 1407.258115 | 1.049221147 |
| homeostatic | 9dpa | 820.2168208 | 380.6247286 | 600.4207747 | -1.106451558 |
| homeostatic | 9dpa | 425.0487728 | 177.0511482 | 301.0499605 | -1.262001749 |
| homeostatic | 9dpa | 1156.406647 | 1503.177959 | 1329.792303 | 0.381051761 |
| homeostatic | 9dpa | 1.004992913 | 79.17756835 | 40.09128063 | 6.266911002 |
| homeostatic | 9dpa | 1142.879928 | 904.3367533 | 1023.608341 | -0.339685588 |
| homeostatic | 9dpa | 0 | 36.37934968 | 18.18967484 | 7.579879675 |
| homeostatic | 9dpa | 241.1033913 | 123.7368242 | 182.4201078 | -0.957964415 |
| homeostatic | 9dpa | 0 | 43.66604372 | 21.83302186 | 7.837707761 |
| homeostatic | 9dpa | 53.77258349 | 152.4201984 | 103.096391 | 1.504075605 |

| | | | | | |
|---|---|---|---|---|---|
| homeostatic | 9dpa | 203.9831563 | 65.08670789 | 134.5349321 | -1.652616163 |
| homeostatic | 9dpa | 359.2815751 | 172.9834829 | 266.132529 | -1.060115141 |
| homeostatic | 9dpa | 342.7751691 | 580.6304902 | 461.7028296 | 0.765575976 |
| homeostatic | 9dpa | 1217.255253 | 2555.091481 | 1886.173367 | 1.070192413 |
| homeostatic | 9dpa | 1.039324985 | 86.28020326 | 43.65976412 | 6.37872143 |
| homeostatic | 9dpa | 623.2942039 | 1070.834186 | 847.0641948 | 0.779662523 |
| homeostatic | 9dpa | 354.8165582 | 2412.460243 | 1383.6384 | 2.766204117 |
| homeostatic | 9dpa | 400.7098869 | 654.0271076 | 527.3684972 | 0.709215812 |
| homeostatic | 9dpa | 145.2725428 | 898.10457 | 521.6885564 | 2.62811704 |
| homeostatic | 9dpa | 0 | 81.0739262 | 40.5369631 | 8.730975874 |
| homeostatic | 9dpa | 1477.943224 | 787.9847 | 1132.963962 | -0.906825496 |
| homeostatic | 9dpa | 1563.132178 | 2214.96098 | 1889.046579 | 0.503094402 |
| homeostatic | 9dpa | 36.25205048 | 91.74401885 | 63.99803466 | 1.340207191 |
| homeostatic | 9dpa | 1516.211136 | 1032.765202 | 1274.488169 | -0.55571607 |
| homeostatic | 9dpa | 1470.000685 | 899.7932077 | 1184.896946 | -0.707854256 |
| homeostatic | 9dpa | 772.9769356 | 1534.306968 | 1153.641952 | 0.988687458 |
| homeostatic | 9dpa | 171.3728199 | 280.4278411 | 225.9003305 | 0.707728415 |
| homeostatic | 9dpa | 15586.86566 | 21027.08005 | 18306.97285 | 0.432036918 |
| homeostatic | 9dpa | 380.1837631 | 614.1578513 | 497.1708072 | 0.696014891 |
| homeostatic | 9dpa | 595.2621399 | 1001.413819 | 798.3379795 | 0.748841398 |
| homeostatic | 9dpa | 551.7507499 | 259.9303907 | 405.8405703 | -1.087041906 |
| homeostatic | 9dpa | 154.3595679 | 31.41216091 | 92.8858644 | -2.307615773 |
| homeostatic | 9dpa | 159.3379162 | 91.5788544 | 125.4583853 | -0.789606095 |
| homeostatic | 9dpa | 7960.105969 | 5803.434267 | 6881.770118 | -0.456175382 |
| homeostatic | 9dpa | 0 | 48.29047154 | 24.14523577 | 7.978399303 |
| homeostatic | 9dpa | 93.79173168 | 258.4348791 | 176.1133054 | 1.459677307 |
| homeostatic | 9dpa | 4011.092378 | 5942.810203 | 4976.951291 | 0.567579878 |
| homeostatic | 9dpa | 1.386671635 | 218.0450984 | 109.715885 | 7.341953993 |
| homeostatic | 9dpa | 56.27694037 | 183.7160453 | 119.9964929 | 1.711878033 |
| homeostatic | 9dpa | 89.56443303 | 600.4319144 | 344.9981737 | 2.74604837 |
| homeostatic | 9dpa | 0.55642741 | 80.14279759 | 40.3496125 | 7.267535718 |
| homeostatic | 9dpa | 218.7859939 | 108.4737393 | 163.6298666 | -1.016977741 |
| homeostatic | 9dpa | 880.1248413 | 1904.006173 | 1392.065507 | 1.114062011 |
| homeostatic | 9dpa | 1363.003571 | 977.941179 | 1170.472375 | -0.480376206 |
| homeostatic | 9dpa | 393.3187649 | 600.7727635 | 497.0457642 | 0.612054123 |
| homeostatic | 9dpa | 13.87496691 | 62.14095314 | 38.00796002 | 2.157536482 |
| homeostatic | 9dpa | 118.6425213 | 342.4944135 | 230.5684674 | 1.526204196 |
| homeostatic | 9dpa | 0 | 101.1788338 | 50.58941691 | 9.048757118 |
| homeostatic | 9dpa | 118.1464525 | 269.4838533 | 193.8151529 | 1.191688688 |
| homeostatic | 9dpa | 37.54274232 | 5.693648025 | 21.61819517 | -2.675984533 |
| homeostatic | 9dpa | 244.9952304 | 84.38821518 | 164.6917228 | -1.541467836 |
| homeostatic | 9dpa | 848.5207221 | 1108.53748 | 978.5291008 | 0.384178435 |
| homeostatic | 9dpa | 320.2981986 | 486.1838751 | 403.2410368 | 0.608494533 |
| homeostatic | 9dpa | 10381.81419 | 16155.9447 | 13268.87944 | 0.638129758 |
| homeostatic | 9dpa | 1661.412477 | 2272.185454 | 1966.798966 | 0.450302733 |

| | | | | | |
|---|---|---|---|---|---|
| homeostatic | 9dpa | 137.6236243 | 67.05388631 | 102.3387553 | -1.045019249 |
| homeostatic | 9dpa | 189.2854835 | 89.27253796 | 139.2790107 | -1.095746393 |
| homeostatic | 9dpa | 1559.96071 | 1114.002031 | 1336.981371 | -0.487542468 |
| homeostatic | 9dpa | 145.1650006 | 253.9747437 | 199.5698721 | 0.810757801 |
| homeostatic | 9dpa | 0 | 39.1765492 | 19.5882746 | 7.679438618 |
| homeostatic | 9dpa | 137.5278818 | 63.67833155 | 100.6031067 | -1.123191089 |
| homeostatic | 9dpa | 34.8890958 | 0 | 17.4445479 | -7.655384026 |
| homeostatic | 9dpa | 9.021907609 | 128.3628885 | 68.69239808 | 3.82635913 |
| homeostatic | 9dpa | 130.6226604 | 63.12775138 | 96.8752059 | -1.037791605 |
| homeostatic | 9dpa | 353.0735639 | 476.4607331 | 414.7671485 | 0.433352327 |
| homeostatic | 9dpa | 27.26909572 | 571.9538176 | 299.6114567 | 4.392358849 |
| homeostatic | 9dpa | 730.9741323 | 380.7007238 | 555.8374281 | -0.940665666 |
| homeostatic | 9dpa | 12.83833829 | 92.87702899 | 52.85768364 | 2.85620818 |
| homeostatic | 9dpa | 364.1257007 | 211.7696507 | 287.9476757 | -0.791429939 |
| homeostatic | 9dpa | 155.029757 | 342.4399896 | 248.7348733 | 1.147090418 |
| homeostatic | 9dpa | 178.3789341 | 106.2602829 | 142.3196085 | -0.7427594 |
| homeostatic | 9dpa | 551.5586434 | 1254.21132 | 902.8849817 | 1.185786233 |
| homeostatic | 9dpa | 69.9825108 | 318.6327109 | 194.3076109 | 2.188099608 |
| homeostatic | 9dpa | 2.148662293 | 118.8006563 | 60.47465931 | 5.811313459 |
| homeostatic | 9dpa | 4122.036381 | 5973.713156 | 5047.874768 | 0.535522408 |
| homeostatic | 9dpa | 112.6826177 | 282.2666371 | 197.4746274 | 1.328566078 |
| homeostatic | 9dpa | 56.85316582 | 167.4028953 | 112.1280306 | 1.55480849 |
| homeostatic | 9dpa | 33.13820649 | 0 | 16.56910324 | -7.578804775 |
| homeostatic | 9dpa | 1010.032675 | 1767.284783 | 1388.658729 | 0.807051733 |
| homeostatic | 9dpa | 99.07331353 | 239.4560821 | 169.2646978 | 1.273425216 |
| homeostatic | 9dpa | 22.84638996 | 134.6408357 | 78.74361283 | 2.544035956 |
| homeostatic | 9dpa | 190.0548119 | 297.2195601 | 243.637186 | 0.642996287 |
| homeostatic | 9dpa | 2443.410906 | 1715.381772 | 2079.396339 | -0.511273193 |
| homeostatic | 9dpa | 1077.242421 | 646.1100065 | 861.6762137 | -0.737462485 |
| homeostatic | 9dpa | 481.0566966 | 263.9261517 | 372.4914242 | -0.874264881 |
| homeostatic | 9dpa | 205.1999164 | 307.2989717 | 256.249444 | 0.590732948 |
| homeostatic | 9dpa | 1250.239417 | 705.3854491 | 977.8124331 | -0.82851849 |
| homeostatic | 9dpa | 1958.58853 | 1293.022131 | 1625.805331 | -0.599679202 |
| homeostatic | 9dpa | 41.27181408 | 430.1040866 | 235.6879503 | 3.385249883 |
| homeostatic | 9dpa | 3087.947373 | 4492.856277 | 3790.401825 | 0.541439466 |
| homeostatic | 9dpa | 1347.941951 | 2330.193341 | 1839.067646 | 0.790054143 |
| homeostatic | 9dpa | 255.8131828 | 446.6110218 | 351.2121023 | 0.803573579 |
| homeostatic | 9dpa | 20168.06443 | 32400.92175 | 26284.49309 | 0.684069074 |
| homeostatic | 9dpa | 5.724054758 | 46.28404235 | 26.00404855 | 3.024689153 |
| homeostatic | 9dpa | 789583.885 | 420312.7145 | 604948.2997 | -0.909627459 |
| homeostatic | 9dpa | 281.3366229 | 1054.213525 | 667.7750739 | 1.905322057 |
| homeostatic | 9dpa | 258.8162407 | 166.3613884 | 212.5888146 | -0.650143738 |
| homeostatic | 9dpa | 40.03626019 | 286.5274332 | 163.2818467 | 2.841804172 |
| homeostatic | 9dpa | 602.5082552 | 420.9700069 | 511.739131 | -0.519736755 |
| homeostatic | 9dpa | 34.41657084 | 86.89255449 | 60.65456267 | 1.333310937 |

| | | | | | |
|---|---|---|---|---|---|
| homeostatic | 9dpa | 177.2166531 | 296.7565346 | 236.9865939 | 0.741953967 |
| homeostatic | 9dpa | 46.75005094 | 99.38171657 | 73.06588376 | 1.087766756 |
| homeostatic | 9dpa | 5281.141186 | 8480.256522 | 6880.698854 | 0.683437655 |
| homeostatic | 9dpa | 149.7097725 | 414.5125877 | 282.1111801 | 1.470670521 |
| homeostatic | 9dpa | 2230.074908 | 3750.727489 | 2990.401198 | 0.750702528 |
| homeostatic | 9dpa | 4949.910769 | 5983.590043 | 5466.750406 | 0.274758726 |
| homeostatic | 9dpa | 2195.019481 | 2944.624972 | 2569.822227 | 0.424002358 |
| homeostatic | 9dpa | 603.3755154 | 402.433894 | 502.9047047 | -0.584826759 |
| homeostatic | 9dpa | 48.26806571 | 233.9777962 | 141.1229309 | 2.271222253 |
| homeostatic | 9dpa | 218.6966944 | 98.0758417 | 158.386268 | -1.153922031 |
| homeostatic | 9dpa | 0 | 71.1184172 | 35.5592086 | 8.543870798 |
| homeostatic | 9dpa | 0 | 71.1184172 | 35.5592086 | 8.543870798 |
| homeostatic | 9dpa | 0 | 71.1184172 | 35.5592086 | 8.543870798 |
| homeostatic | 9dpa | 241.2410208 | 145.8118564 | 193.5264386 | -0.729357019 |
| homeostatic | 9dpa | 270.8789021 | 134.7792093 | 202.8290557 | -1.00996206 |
| homeostatic | 9dpa | 739.7598099 | 441.8987958 | 590.8293028 | -0.744131881 |
| homeostatic | 9dpa | 270.339984 | 146.4233339 | 208.3816589 | -0.895952379 |
| homeostatic | 9dpa | 3576.002694 | 4949.427812 | 4262.715253 | 0.468804932 |
| homeostatic | 9dpa | 248.576757 | 506.1661646 | 377.3714608 | 1.025762734 |
| homeostatic | 9dpa | 4.145131354 | 32.84263308 | 18.49388221 | 2.998893564 |
| homeostatic | 9dpa | 172.8179072 | 98.85445823 | 135.8361827 | -0.810148201 |
| homeostatic | 9dpa | 136.2192839 | 34.64712929 | 85.43320661 | -1.955061126 |
| homeostatic | 9dpa | 136.2192839 | 34.64712929 | 85.43320661 | -1.955061126 |
| homeostatic | 9dpa | 136.2192839 | 34.64712929 | 85.43320661 | -1.955061126 |
| homeostatic | 9dpa | 136.2192839 | 34.64712929 | 85.43320661 | -1.955061126 |
| homeostatic | 9dpa | 111.3623529 | 299.8523509 | 205.6073519 | 1.428085308 |
| homeostatic | 9dpa | 598.5647105 | 791.628569 | 695.0966397 | 0.400168996 |
| homeostatic | 9dpa | 577.2993358 | 841.9071421 | 709.6032389 | 0.548369064 |
| homeostatic | 9dpa | 926.793894 | 1486.722565 | 1206.758229 | 0.680845621 |
| homeostatic | 9dpa | 23.17841905 | 101.8874021 | 62.53291059 | 2.136797787 |
| homeostatic | 9dpa | 20.86760825 | 150.016298 | 85.44195315 | 2.8415914 |
| homeostatic | 9dpa | 1300.790963 | 2072.11587 | 1686.453417 | 0.673396284 |
| homeostatic | 9dpa | 138.3628777 | 64.86946624 | 101.616172 | -1.090019224 |
| homeostatic | 9dpa | 468.6809387 | 736.0547966 | 602.3678677 | 0.64793125 |
| homeostatic | 9dpa | 402.1924719 | 663.3237676 | 532.7581198 | 0.723218967 |
| homeostatic | 9dpa | 176.0763427 | 392.6472442 | 284.3617935 | 1.154939985 |
| homeostatic | 9dpa | 3285.325411 | 2023.678647 | 2654.502029 | -0.699611473 |
| homeostatic | 9dpa | 273.5324976 | 2471.452944 | 1372.492721 | 3.176157724 |
| homeostatic | 9dpa | 159.0342063 | 294.2896916 | 226.6619489 | 0.890016906 |
| homeostatic | 9dpa | 197.6410933 | 317.3365342 | 257.4888138 | 0.678286197 |
| homeostatic | 9dpa | 0 | 36.75918288 | 18.37959144 | 7.587191517 |
| homeostatic | 9dpa | 830.8594307 | 1155.477821 | 993.168626 | 0.477020002 |
| homeostatic | 9dpa | 73.29394871 | 150.6714212 | 111.9826849 | 1.031705987 |
| homeostatic | 9dpa | 2719.553968 | 1724.899691 | 2222.226829 | -0.657018563 |
| homeostatic | 9dpa | 2696.84488 | 1604.34914 | 2150.59701 | -0.750112333 |

| | | | | | |
|---|---|---|---|---|---|
| homeostatic | 9dpa | 6577.778143 | 9000.663605 | 7789.220874 | 0.452728988 |
| homeostatic | 9dpa | 407.5751963 | 635.3461385 | 521.4606674 | 0.640693871 |
| homeostatic | 9dpa | 622.0292366 | 795.9919215 | 709.0105791 | 0.359283429 |
| homeostatic | 9dpa | 461.2498388 | 626.1651323 | 543.7074855 | 0.439796175 |
| homeostatic | 9dpa | 111.9211847 | 307.4276086 | 209.6743966 | 1.458809612 |
| homeostatic | 9dpa | 5.082768683 | 56.4778448 | 30.78030674 | 3.495373627 |
| homeostatic | 9dpa | 267.9630305 | 468.1384688 | 368.0507496 | 0.80771458 |
| homeostatic | 9dpa | 16.55060884 | 74.5807725 | 45.56569067 | 2.173715978 |
| homeostatic | 9dpa | 237.7455655 | 349.9302223 | 293.8378939 | 0.55714044 |
| homeostatic | 9dpa | 641.8113811 | 358.5288315 | 500.1701063 | -0.844574567 |
| homeostatic | 9dpa | 5.676411209 | 41.23879649 | 23.45760385 | 2.855909163 |
| homeostatic | 9dpa | 559.4554251 | 920.3947267 | 739.9250759 | 0.716983621 |
| homeostatic | 9dpa | 180.3090873 | 285.0830699 | 232.6960786 | 0.65385975 |
| homeostatic | 9dpa | 169.9593826 | 99.75809953 | 134.8587411 | -0.781094327 |
| homeostatic | 9dpa | 759.7090311 | 1307.443943 | 1033.576487 | 0.782023439 |
| homeostatic | 9dpa | 95.59899616 | 187.6198007 | 141.6093984 | 0.977129338 |
| homeostatic | 9dpa | 0 | 28.52441654 | 14.26220827 | 7.227907148 |
| homeostatic | 9dpa | 1203.090831 | 1814.659547 | 1508.875189 | 0.59340782 |
| homeostatic | 9dpa | 426.1536414 | 294.416935 | 360.2852882 | -0.536864407 |
| homeostatic | 9dpa | 2.116763068 | 36.03521152 | 19.0759873 | 4.111114555 |
| homeostatic | 9dpa | 1447.77679 | 898.880616 | 1173.328703 | -0.687108742 |
| homeostatic | 9dpa | 159.9105196 | 330.2324938 | 245.0715067 | 1.047766966 |
| homeostatic | 9dpa | 1500.97489 | 802.3310587 | 1151.652974 | -0.904025405 |
| homeostatic | 9dpa | 1.023375372 | 34.22823701 | 17.62580619 | 5.044817503 |
| homeostatic | 9dpa | 8586.148478 | 11500.62065 | 10043.38457 | 0.421988444 |
| homeostatic | 9dpa | 534.1982119 | 786.2271699 | 660.2126909 | 0.55775127 |
| homeostatic | 9dpa | 1389.135321 | 2536.065917 | 1962.600619 | 0.868713325 |
| homeostatic | 9dpa | 1266.722925 | 1564.045254 | 1415.384089 | 0.307091794 |
| homeostatic | 9dpa | 4.422915878 | 41.31079747 | 22.86685667 | 3.180228604 |
| homeostatic | 9dpa | 2099.861903 | 1379.970087 | 1739.915995 | -0.60615502 |
| homeostatic | 9dpa | 16.56394133 | 64.93726515 | 40.75060324 | 1.971002024 |
| homeostatic | 9dpa | 151.7597263 | 72.69352302 | 112.2266246 | -1.072007881 |
| homeostatic | 9dpa | 2164.860969 | 2750.839143 | 2457.850056 | 0.344928395 |
| homeostatic | 9dpa | 469.4962776 | 295.4881674 | 382.4922225 | -0.664671896 |
| homeostatic | 9dpa | 685.5472412 | 1226.356176 | 955.9517087 | 0.839232767 |
| homeostatic | 9dpa | 723.3860422 | 494.8806206 | 609.1333314 | -0.549606477 |
| homeostatic | 9dpa | 10.54987524 | 68.51265469 | 39.53126496 | 2.695696046 |
| homeostatic | 9dpa | 2739.991534 | 3588.762747 | 3164.377141 | 0.38822127 |
| homeostatic | 9dpa | 646.7884175 | 858.1548995 | 752.4716585 | 0.41256881 |
| homeostatic | 9dpa | 3339.791034 | 4404.844427 | 3872.317731 | 0.399312923 |
| homeostatic | 9dpa | 1179.157056 | 722.815849 | 950.9864524 | -0.703717408 |
| homeostatic | 9dpa | 202244.3242 | 273661.3349 | 237952.8295 | 0.436295751 |
| homeostatic | 9dpa | 503.6194221 | 257.3659668 | 380.4926945 | -0.969452051 |
| homeostatic | 9dpa | 162.1812556 | 284.5519936 | 223.3666246 | 0.809765504 |
| homeostatic | 9dpa | 2.499526455 | 56.9905248 | 29.74502563 | 4.566078718 |

| | | | | | |
|---|---|---|---|---|---|
| homeostatic | 9dpa | 119.3867014 | 61.19458242 | 90.2906419 | -0.966290587 |
| homeostatic | 9dpa | 125.7543882 | 342.9008982 | 234.3276432 | 1.450643907 |
| homeostatic | 9dpa | 792.5281196 | 457.1148581 | 624.8214888 | -0.798445131 |
| homeostatic | 9dpa | 131.1436129 | 73.87365295 | 102.5086329 | -0.838244158 |
| homeostatic | 9dpa | 489.6312389 | 754.7050465 | 622.1681427 | 0.628086192 |
| homeostatic | 9dpa | 160.0232395 | 66.53584319 | 113.2795413 | -1.266209047 |
| homeostatic | 9dpa | 535.5838083 | 301.0151173 | 418.2994628 | -0.83282037 |
| homeostatic | 9dpa | 197.9606831 | 95.4899436 | 146.7253134 | -1.055913839 |
| homeostatic | 9dpa | 10.07830649 | 77.1990874 | 43.63869695 | 2.923389195 |
| homeostatic | 9dpa | 977.0044803 | 591.8223034 | 784.4133919 | -0.722955021 |
| homeostatic | 9dpa | 39.5889794 | 0.166966592 | 19.877973 | -7.117322453 |
| homeostatic | 9dpa | 25.75920306 | 156.1679689 | 90.96358597 | 2.607666081 |
| homeostatic | 9dpa | 209.1995 | 117.5155746 | 163.3575373 | -0.838508292 |
| homeostatic | 9dpa | 3.657162798 | 75.29104786 | 39.47410533 | 4.372993495 |
| homeostatic | 9dpa | 9.252701657 | 83.88526385 | 46.56898275 | 3.19390432 |
| homeostatic | 9dpa | 88.56421102 | 214.8447071 | 151.7044591 | 1.274226213 |
| homeostatic | 9dpa | 68.32324901 | 0 | 34.1616245 | -8.625526025 |
| homeostatic | 9dpa | 237.3559581 | 368.0454469 | 302.7007025 | 0.631132187 |
| homeostatic | 9dpa | 0.832882359 | 92.32165835 | 46.57727036 | 6.857462615 |
| homeostatic | 9dpa | 8.339928527 | 110.2205738 | 59.28025116 | 3.726802213 |
| homeostatic | 9dpa | 1458.59101 | 2459.497867 | 1959.044438 | 0.753485381 |
| homeostatic | 9dpa | 1060.340638 | 747.1100093 | 903.7253236 | -0.509195056 |
| homeostatic | 9dpa | 3890.09548 | 2722.605047 | 3306.350264 | -0.514167906 |
| homeostatic | 9dpa | 46.5775274 | 139.8101889 | 93.19385813 | 1.594863294 |
| homeostatic | 9dpa | 419.753294 | 567.1160921 | 493.434693 | 0.435379392 |
| homeostatic | 9dpa | 90.37717917 | 210.6992213 | 150.5382003 | 1.217600475 |
| homeostatic | 9dpa | 2545.497659 | 3090.594069 | 2818.045864 | 0.279614437 |
| homeostatic | 9dpa | 474.3986916 | 772.4826107 | 623.4406511 | 0.70539956 |
| homeostatic | 9dpa | 163.245124 | 67.51275841 | 115.3789412 | -1.273717479 |
| homeostatic | 9dpa | 351.922067 | 535.801946 | 443.8620065 | 0.608336024 |
| homeostatic | 9dpa | 1156.407244 | 492.85401 | 824.6306268 | -1.231906452 |
| homeostatic | 9dpa | 1286.004097 | 831.541789 | 1058.772943 | -0.627758456 |
| homeostatic | 9dpa | 7.384543207 | 78.86669799 | 43.1256206 | 3.42640393 |
| homeostatic | 9dpa | 0 | 33.78668324 | 16.89334162 | 7.468168076 |
| homeostatic | 9dpa | 394.430719 | 636.9915987 | 515.7111588 | 0.692172041 |
| homeostatic | 9dpa | 0 | 39.10117736 | 19.55058868 | 7.675862077 |
| homeostatic | 9dpa | 1254.186413 | 1904.238049 | 1579.212231 | 0.602808987 |
| homeostatic | 9dpa | 698.8275801 | 933.7104781 | 816.2690291 | 0.418977906 |
| homeostatic | 9dpa | 69.1343352 | 131.0891373 | 100.1117363 | 0.928842982 |
| homeostatic | 9dpa | 23.51638231 | 158.3398651 | 90.92812372 | 2.756058407 |
| homeostatic | 9dpa | 322.1788551 | 202.0362198 | 262.1075374 | -0.676728113 |
| homeostatic | 9dpa | 21.91429 | 97.13863177 | 59.52646089 | 2.143102998 |
| homeostatic | 9dpa | 81.98025656 | 307.571708 | 194.7759823 | 1.908549026 |
| homeostatic | 9dpa | 6.559351359 | 133.4565966 | 70.00797396 | 4.338722004 |
| homeostatic | 9dpa | 19.51352853 | 88.37219721 | 53.94286287 | 2.18455483 |

| | | | | | |
|---|---|---|---|---|---|
| homeostatic | 9dpa | 0 | 31.77651921 | 15.8882596 | 7.37993838 |
| homeostatic | 9dpa | 298.3643345 | 168.0389462 | 233.2016404 | -0.834117415 |
| homeostatic | 9dpa | 1494.244183 | 644.2467946 | 1069.245489 | -1.214097261 |
| homeostatic | 9dpa | 174.6876436 | 260.6121539 | 217.6498987 | 0.577358057 |
| homeostatic | 9dpa | 1852.173386 | 3944.753073 | 2898.463229 | 1.090945922 |
| homeostatic | 9dpa | 2561.752371 | 2917.950198 | 2739.851284 | 0.187830438 |
| homeostatic | 9dpa | 43.07110987 | 120.6147317 | 81.84292079 | 1.493971155 |
| homeostatic | 9dpa | 100.4886361 | 245.9673591 | 173.2279976 | 1.290743358 |
| homeostatic | 9dpa | 6.105059389 | 35.62652634 | 20.86579287 | 2.563057303 |
| homeostatic | 9dpa | 537.848796 | 719.5889799 | 628.718888 | 0.424363658 |
| homeostatic | 9dpa | 1375.44514 | 2030.34093 | 1702.893035 | 0.563446344 |
| homeostatic | 9dpa | 259.1760791 | 466.4742594 | 362.8251693 | 0.850369885 |
| homeostatic | 9dpa | 639.460252 | 448.5764581 | 544.018355 | -0.51664182 |
| homeostatic | 9dpa | 283.5098988 | 461.9177682 | 372.7138335 | 0.708742298 |
| homeostatic | 9dpa | 13.19959367 | 51.73634523 | 32.46796945 | 1.948853502 |
| homeostatic | 9dpa | 168.5529569 | 288.2264622 | 228.3897096 | 0.77814486 |
| homeostatic | 9dpa | 664.095303 | 381.522022 | 522.8086625 | -0.797713604 |
| homeostatic | 9dpa | 853.0362933 | 598.786974 | 725.9116336 | -0.51427336 |
| homeostatic | 9dpa | 1329.18449 | 3485.626215 | 2407.405352 | 1.391235804 |
| homeostatic | 9dpa | 205.3832947 | 376.5231504 | 290.9532226 | 0.869997466 |
| homeostatic | 9dpa | 51.53470962 | 116.802382 | 84.16854583 | 1.18028022 |
| homeostatic | 9dpa | 210.5319647 | 85.0128307 | 147.7723977 | -1.31725827 |
| homeostatic | 9dpa | 199.527471 | 128.6548838 | 164.0911774 | -0.633679555 |
| homeostatic | 9dpa | 21.51357333 | 83.88944657 | 52.70150995 | 1.951632101 |
| homeostatic | 9dpa | 387.6206385 | 261.8752823 | 324.7479604 | -0.564109353 |
| homeostatic | 9dpa | 2941.733977 | 2081.027538 | 2511.380758 | -0.499125997 |
| homeostatic | 9dpa | 220.5432651 | 139.523609 | 180.0334371 | -0.672247794 |
| homeostatic | 9dpa | 5461.616719 | 4032.16728 | 4746.891999 | -0.437866214 |
| homeostatic | 9dpa | 1.334836483 | 61.23287919 | 31.28385783 | 5.550920152 |
| homeostatic | 9dpa | 403.33415 | 743.5176919 | 573.4259209 | 0.881120914 |
| homeostatic | 9dpa | 166.5605329 | 102.6625889 | 134.6115609 | -0.707862529 |
| homeostatic | 9dpa | 1936.611197 | 3122.916264 | 2529.763731 | 0.690281083 |
| homeostatic | 9dpa | 0 | 33.97960242 | 16.98980121 | 7.472992971 |
| homeostatic | 9dpa | 573.5630445 | 920.0630659 | 746.8130552 | 0.684765979 |
| homeostatic | 9dpa | 18.65698745 | 72.4961592 | 45.57657332 | 1.9466424 |
| homeostatic | 9dpa | 380.0956577 | 1341.236232 | 860.6659448 | 1.818607874 |
| homeostatic | 9dpa | 715.6256411 | 1177.378814 | 946.5022274 | 0.719278187 |
| homeostatic | 9dpa | 22.23031125 | 113.1609332 | 67.69562222 | 2.356934582 |
| homeostatic | 9dpa | 42402.90944 | 60202.33027 | 51302.61986 | 0.505684322 |
| homeostatic | 9dpa | 2303.626767 | 3742.324432 | 3022.975599 | 0.700836522 |
| homeostatic | 9dpa | 678.327309 | 1332.524029 | 1005.425669 | 0.974180751 |
| homeostatic | 9dpa | 724.6239357 | 942.7309883 | 833.677462 | 0.37841116 |
| homeostatic | 9dpa | 706.8751866 | 492.7532807 | 599.8142336 | -0.524923382 |
| homeostatic | 9dpa | 977.0570852 | 1350.467073 | 1163.762079 | 0.465549454 |
| homeostatic | 9dpa | 1205.752855 | 1604.137805 | 1404.94533 | 0.412858099 |

| | | | | | |
|---|---|---|---|---|---|
| homeostatic | 9dpa | 18.90129826 | 81.10358324 | 50.00244075 | 2.102874277 |
| homeostatic | 9dpa | 1433.068617 | 2390.394589 | 1911.731603 | 0.73866026 |
| homeostatic | 9dpa | 949.9005837 | 265.7327883 | 607.816686 | -1.839986715 |
| homeostatic | 9dpa | 73.64364461 | 33.26128941 | 53.45246701 | -1.163528197 |
| homeostatic | 9dpa | 561.4298949 | 401.9954094 | 481.7126521 | -0.48853808 |
| homeostatic | 9dpa | 1121.277828 | 830.4676523 | 975.8727402 | -0.433909904 |
| homeostatic | 9dpa | 330.56527 | 216.1174545 | 273.3413623 | -0.618993145 |
| homeostatic | 9dpa | 2894.124015 | 4437.006526 | 3665.565271 | 0.615986638 |
| homeostatic | 9dpa | 2041.719377 | 3035.147924 | 2538.43365 | 0.571919315 |
| homeostatic | 9dpa | 10093.33148 | 16178.95005 | 13136.14076 | 0.680782906 |
| homeostatic | 9dpa | 266.1314367 | 508.816653 | 387.4740449 | 0.930315449 |
| homeostatic | 9dpa | 730.2809273 | 553.8514985 | 642.0662129 | -0.395808546 |
| homeostatic | 9dpa | 16.57530496 | 281.5965144 | 149.0859097 | 4.094705708 |
| homeostatic | 9dpa | 972.7731617 | 726.2037254 | 849.4884436 | -0.420046755 |
| homeostatic | 9dpa | 334.2200891 | 575.481292 | 454.8506906 | 0.787390807 |
| homeostatic | 9dpa | 540.5342206 | 726.3121942 | 633.4232074 | 0.426599079 |
| homeostatic | 9dpa | 0 | 28.43435446 | 14.21717723 | 7.218645126 |
| homeostatic | 9dpa | 850.1619026 | 446.5494964 | 648.3556995 | -0.925175126 |
| homeostatic | 9dpa | 109.0393764 | 310.8692761 | 209.9543262 | 1.511613404 |
| homeostatic | 9dpa | 2092.1672 | 2795.46904 | 2443.81812 | 0.41902602 |
| homeostatic | 9dpa | 116.1493753 | 43.18089142 | 79.66513334 | -1.417870903 |
| homeostatic | 9dpa | 156.4605943 | 357.9253313 | 257.1929628 | 1.191554418 |
| homeostatic | 9dpa | 92.83523915 | 31.45472653 | 62.14498284 | -1.564343235 |
| homeostatic | 9dpa | 35.30173373 | 125.4014788 | 80.35160626 | 1.835834588 |
| homeostatic | 9dpa | 146.4623838 | 78.91726048 | 112.6898222 | -0.898641786 |
| homeostatic | 9dpa | 449.0363794 | 1090.785731 | 769.9110553 | 1.281450896 |
| homeostatic | 9dpa | 224.3695638 | 1047.059679 | 635.7146214 | 2.222806077 |
| homeostatic | 9dpa | 296.8694888 | 452.1941814 | 374.5318351 | 0.604263268 |
| homeostatic | 9dpa | 233.7171449 | 53.81040147 | 143.7637732 | -2.121572991 |
| homeostatic | 9dpa | 1549.290092 | 1881.066021 | 1715.178056 | 0.279752345 |
| homeostatic | 9dpa | 1568.475629 | 1044.606176 | 1306.540902 | -0.588149463 |
| homeostatic | 9dpa | 65.82671093 | 9.356603098 | 37.59165701 | -2.835681117 |
| homeostatic | 9dpa | 224.5578789 | 409.8678655 | 317.2128722 | 0.871248717 |
| homeostatic | 9dpa | 56.59126279 | 0 | 28.29563139 | -8.353642158 |
| homeostatic | 9dpa | 3150.350016 | 2377.261486 | 2763.805751 | -0.406646724 |
| homeostatic | 9dpa | 97.89778938 | 42.66562208 | 70.28170573 | -1.213318265 |
| homeostatic | 9dpa | 362.7763665 | 721.3026851 | 542.0395258 | 0.991763197 |
| homeostatic | 9dpa | 565.1214882 | 380.8508648 | 472.9861765 | -0.572439955 |
| homeostatic | 9dpa | 2335.455518 | 1593.713969 | 1964.584744 | -0.550603217 |
| homeostatic | 9dpa | 2112.966996 | 2999.134738 | 2556.050867 | 0.505919198 |
| homeostatic | 9dpa | 469.7875035 | 653.7878059 | 561.7876547 | 0.481023624 |
| homeostatic | 9dpa | 399.0702048 | 540.898546 | 469.9843754 | 0.438449459 |
| homeostatic | 9dpa | 43.54130659 | 138.1446847 | 90.84299564 | 1.671609699 |
| homeostatic | 9dpa | 1992.176528 | 1294.434571 | 1643.30555 | -0.623641226 |
| homeostatic | 9dpa | 690.5422262 | 1218.265221 | 954.4037236 | 0.817462764 |

| | | | | | |
|---|---|---|---|---|---|
| homeostatic | 9dpa | 77.08596297 | 146.5587468 | 111.8223549 | 0.929003707 |
| homeostatic | 9dpa | 669.9533497 | 395.5272456 | 532.7402977 | -0.764979574 |
| homeostatic | 9dpa | 95.09346347 | 42.80756573 | 68.9505146 | -1.159280688 |
| homeostatic | 9dpa | 705.2426682 | 987.802176 | 846.5224221 | 0.489146959 |
| homeostatic | 9dpa | 59.35973632 | 1.307397757 | 30.33356704 | -5.363312771 |
| homeostatic | 9dpa | 7.315410262 | 45.0606664 | 26.18803833 | 2.628660207 |
| homeostatic | 9dpa | 1442.154311 | 2728.061551 | 2085.107931 | 0.920056109 |
| homeostatic | 9dpa | 413.9505959 | 609.2720916 | 511.6113438 | 0.561507008 |
| homeostatic | 9dpa | 124.525366 | 248.5102245 | 186.5177952 | 0.995112414 |
| homeostatic | 9dpa | 11548.53496 | 14356.87893 | 12952.70695 | 0.314202402 |
| homeostatic | 9dpa | 19.18505175 | 57.78631634 | 38.48568404 | 1.602954714 |
| homeostatic | 9dpa | 489.2466973 | 876.2014296 | 682.7240634 | 0.839366952 |
| homeostatic | 9dpa | 338.6916001 | 519.5190321 | 429.1053161 | 0.620971755 |
| homeostatic | 9dpa | 11344.48458 | 17451.25572 | 14397.87015 | 0.621470033 |
| homeostatic | 9dpa | 379.1233733 | 241.7949756 | 310.4591745 | -0.653198709 |
| homeostatic | 9dpa | 294.7234967 | 152.9547123 | 223.8391045 | -0.954128029 |
| homeostatic | 9dpa | 3266.591183 | 4524.560592 | 3895.575887 | 0.470319468 |
| homeostatic | 9dpa | 381.9821605 | 509.0341617 | 445.5081611 | 0.41647315 |
| homeostatic | 9dpa | 28.75477967 | 96.08149365 | 62.41813666 | 1.733621485 |
| homeostatic | 9dpa | 122.4407891 | 35.76665596 | 79.10372251 | -1.750860175 |
| homeostatic | 9dpa | 0 | 46.97090327 | 23.48545164 | 7.940453469 |
| homeostatic | 9dpa | 305.1095094 | 616.0443384 | 460.5769239 | 1.015125194 |
| homeostatic | 9dpa | 1101.186936 | 1441.231487 | 1271.209211 | 0.390969063 |
| homeostatic | 9dpa | 1048.718504 | 614.4944623 | 831.6064831 | -0.76962366 |
| homeostatic | 9dpa | 2494.95917 | 3163.979786 | 2829.469478 | 0.343586408 |
| homeostatic | 9dpa | 60.33749759 | 111.2244659 | 85.78098174 | 0.894523155 |
| homeostatic | 9dpa | 561.4062912 | 994.6632004 | 778.0347458 | 0.824427408 |
| homeostatic | 9dpa | 7.804258196 | 60.13543023 | 33.96984421 | 2.95174091 |
| homeostatic | 9dpa | 42.80232158 | 1.348173836 | 22.07524771 | -4.959158155 |
| homeostatic | 9dpa | 705.5473035 | 1290.06563 | 997.8064666 | 0.872009334 |
| homeostatic | 9dpa | 17164.11319 | 21463.52205 | 19313.81762 | 0.322573379 |
| homeostatic | 9dpa | 132.5640843 | 288.8297738 | 210.696929 | 1.120563923 |
| homeostatic | 9dpa | 854.8349334 | 1148.015846 | 1001.42539 | 0.427463582 |
| homeostatic | 9dpa | 282.9367906 | 63.55024865 | 173.2435196 | -2.158038295 |
| homeostatic | 9dpa | 1327.709069 | 2525.422207 | 1926.565638 | 0.927401804 |
| homeostatic | 9dpa | 448.4415696 | 1008.709561 | 728.5755653 | 1.1700182 |
| homeostatic | 9dpa | 56.10409315 | 145.5931601 | 100.8486266 | 1.384672618 |
| homeostatic | 9dpa | 147.5852355 | 243.8240435 | 195.7046395 | 0.731249411 |
| homeostatic | 9dpa | 9679.249021 | 12633.3676 | 11156.30831 | 0.384204963 |
| homeostatic | 9dpa | 86.03800097 | 37.66730842 | 61.85265469 | -1.173905839 |
| homeostatic | 9dpa | 503.6973944 | 687.2606328 | 595.4790136 | 0.447931722 |
| homeostatic | 9dpa | 300.6351271 | 437.9334194 | 369.2842732 | 0.53829409 |
| homeostatic | 9dpa | 86.94707184 | 199.7133551 | 143.3302135 | 1.19927138 |
| homeostatic | 9dpa | 157.9140286 | 353.5578881 | 255.7359584 | 1.159410356 |
| homeostatic | 9dpa | 0 | 39.06092805 | 19.53046403 | 7.673464621 |

| | | | | | |
|---|---|---|---|---|---|
| homeostatic | 9dpa | 97.99063928 | 186.0193082 | 142.0049737 | 0.917750911 |
| homeostatic | 9dpa | 536.242908 | 361.7645111 | 449.0037095 | -0.571837697 |
| homeostatic | 9dpa | 26.11121688 | 81.92862373 | 54.01992031 | 1.649753174 |
| homeostatic | 9dpa | 184.5609143 | 371.210369 | 277.8856416 | 1.013732866 |
| homeostatic | 9dpa | 11.18962645 | 43.37061047 | 27.28011846 | 1.953871052 |
| homeostatic | 9dpa | 115.712278 | 59.78732964 | 87.74980382 | -0.95692572 |
| homeostatic | 9dpa | 832.8030187 | 1328.949185 | 1080.876102 | 0.672763326 |
| homeostatic | 9dpa | 4180.536735 | 6132.343286 | 5156.44001 | 0.552608371 |
| homeostatic | 9dpa | 328.3098987 | 186.5666131 | 257.4382559 | -0.81221651 |
| homeostatic | 9dpa | 37.26902529 | 116.6720831 | 76.97055418 | 1.650295725 |
| homeostatic | 9dpa | 672.7343411 | 436.6784649 | 554.706403 | -0.625410635 |
| homeostatic | 9dpa | 242.4047518 | 349.887607 | 296.1461794 | 0.530887222 |
| homeostatic | 9dpa | 0 | 27.61813457 | 13.80906728 | 7.175308988 |
| homeostatic | 9dpa | 3047.399805 | 3925.184792 | 3486.292298 | 0.365721296 |
| homeostatic | 9dpa | 186.8414888 | 119.4859205 | 153.1637046 | -0.651561736 |
| homeostatic | 9dpa | 2593.580427 | 3819.235916 | 3206.408171 | 0.558901096 |
| homeostatic | 9dpa | 266.299967 | 175.6067229 | 220.953345 | -0.600479818 |
| homeostatic | 9dpa | 601.3568082 | 1602.427167 | 1101.891988 | 1.413177249 |
| homeostatic | 9dpa | 1512.409488 | 2241.869324 | 1877.139406 | 0.568043589 |
| homeostatic | 9dpa | 0 | 31.4893216 | 15.7446608 | 7.362000023 |
| homeostatic | 9dpa | 534.6535505 | 796.8596056 | 665.756578 | 0.576093587 |
| homeostatic | 9dpa | 2309.273861 | 1573.868021 | 1941.570941 | -0.553714585 |
| homeostatic | 9dpa | 413.1712038 | 244.9368704 | 329.0540371 | -0.75502399 |
| homeostatic | 9dpa | 199.815422 | 115.5874272 | 157.7014246 | -0.799459746 |
| homeostatic | 9dpa | 198.792175 | 114.8305977 | 156.8113864 | -0.795810617 |
| homeostatic | 9dpa | 1313.585222 | 1698.540355 | 1506.062789 | 0.37122172 |
| homeostatic | 9dpa | 484.3689375 | 636.7031498 | 560.5360437 | 0.397790444 |
| homeostatic | 9dpa | 362.6397347 | 548.7987227 | 455.7192287 | 0.597708735 |
| homeostatic | 9dpa | 8993.616563 | 4555.48441 | 6774.550486 | -0.981504263 |
| homeostatic | 9dpa | 25.76366495 | 62.73185798 | 44.24776146 | 1.282203227 |
| homeostatic | 9dpa | 2218.500999 | 1234.517027 | 1726.509013 | -0.845844036 |
| homeostatic | 9dpa | 220.5342893 | 77.19225457 | 148.8632719 | -1.51535735 |
| homeostatic | 9dpa | 1461.708984 | 2781.151957 | 2121.43047 | 0.927404812 |
| homeostatic | 9dpa | 483.4388926 | 1380.261128 | 931.8500104 | 1.513768442 |
| homeostatic | 9dpa | 447.5157498 | 698.4378634 | 572.9768066 | 0.644769108 |
| homeostatic | 9dpa | 704.8982531 | 1128.974504 | 916.9363787 | 0.679390244 |
| homeostatic | 9dpa | 182.7299548 | 119.2517623 | 150.9908585 | -0.624875735 |
| homeostatic | 9dpa | 137.4829742 | 56.36178571 | 96.92237996 | -1.289924608 |
| homeostatic | 9dpa | 441.2414365 | 729.8356184 | 585.5385275 | 0.725639911 |
| homeostatic | 9dpa | 390.8240898 | 225.5076897 | 308.1658897 | -0.792381211 |
| homeostatic | 9dpa | 275.1885152 | 466.7649708 | 370.976743 | 0.764354507 |
| homeostatic | 9dpa | 1044.489546 | 1400.48605 | 1222.487798 | 0.425487304 |
| homeostatic | 9dpa | 27.0706511 | 67.81819281 | 47.44442196 | 1.323409596 |
| homeostatic | 9dpa | 419.7519239 | 556.8749207 | 488.3134223 | 0.410859543 |
| homeostatic | 9dpa | 419.1185045 | 283.4896324 | 351.3040684 | -0.569055938 |

| | | | | | |
|---|---|---|---|---|---|
| homeostatic | 9dpa | 94.93885841 | 161.6256643 | 128.2822614 | 0.758618712 |
| homeostatic | 9dpa | 496.375052 | 779.3176469 | 637.8463495 | 0.652353722 |
| homeostatic | 9dpa | 2312.867767 | 2945.803663 | 2629.335715 | 0.348451224 |
| homeostatic | 9dpa | 176.4284343 | 97.82402099 | 137.1262276 | -0.862473219 |
| homeostatic | 9dpa | 608.5368207 | 1550.212851 | 1079.374836 | 1.349927125 |
| homeostatic | 9dpa | 46.57395649 | 16.80088329 | 31.68741989 | -1.477738283 |
| homeostatic | 9dpa | 59.20865595 | 129.3497198 | 94.2791879 | 1.127141782 |
| homeostatic | 9dpa | 3998.172245 | 5478.41562 | 4738.293933 | 0.454644109 |
| homeostatic | 9dpa | 181.6710858 | 110.1614898 | 145.9162878 | -0.711665549 |
| homeostatic | 9dpa | 103.7903908 | 43.38280981 | 73.5866003 | -1.26968165 |
| homeostatic | 9dpa | 65.43709768 | 27.09190559 | 46.26450163 | -1.260558147 |
| homeostatic | 9dpa | 11.79116236 | 111.32865 | 61.55990619 | 3.24758919 |
| homeostatic | 9dpa | 32.48238639 | 86.42114891 | 59.45176765 | 1.406189956 |
| homeostatic | 9dpa | 20.96636647 | 140.772306 | 80.86933626 | 2.758081454 |
| homeostatic | 9dpa | 62.68117494 | 202.4033316 | 132.5422533 | 1.692806637 |
| homeostatic | 9dpa | 39.18325763 | 147.0818953 | 93.13257647 | 1.907394614 |
| homeostatic | 9dpa | 125.7662121 | 57.38987057 | 91.57804131 | -1.134162572 |
| homeostatic | 9dpa | 2785.670204 | 2054.201539 | 2419.935872 | -0.438333677 |
| homeostatic | 9dpa | 803.0266027 | 981.107531 | 892.0670668 | 0.291289644 |
| homeostatic | 9dpa | 317.4429882 | 182.3907385 | 249.9168634 | -0.801302885 |
| homeostatic | 9dpa | 35.02685568 | 86.495819 | 60.76133734 | 1.302961424 |
| homeostatic | 9dpa | 737.1474425 | 481.1161904 | 609.1318164 | -0.616414066 |
| homeostatic | 9dpa | 824.879958 | 1253.316864 | 1039.098411 | 0.603893346 |
| homeostatic | 9dpa | 482.4430192 | 753.4613568 | 617.952188 | 0.643121934 |
| homeostatic | 9dpa | 749.8654451 | 1174.376317 | 962.1208812 | 0.646375268 |
| homeostatic | 9dpa | 1164.915189 | 896.2954566 | 1030.605323 | -0.377390953 |
| homeostatic | 9dpa | 2844.40856 | 5466.291417 | 4155.349988 | 0.942376489 |
| homeostatic | 9dpa | 733.6738638 | 2080.114087 | 1406.893975 | 1.504037692 |
| homeostatic | 9dpa | 392.4862903 | 299.3085353 | 345.8974128 | -0.391574439 |
| homeostatic | 9dpa | 645.7022883 | 1015.58604 | 830.6441643 | 0.654933205 |
| homeostatic | 9dpa | 4373.423733 | 2688.043714 | 3530.733723 | -0.702641464 |
| homeostatic | 9dpa | 834.2086378 | 1089.527046 | 961.867842 | 0.385513154 |
| homeostatic | 9dpa | 531.279422 | 351.0980025 | 441.1887123 | -0.602703304 |
| homeostatic | 9dpa | 423.5359956 | 721.4379812 | 572.4869884 | 0.765960005 |
| homeostatic | 9dpa | 182.4926179 | 383.2263994 | 282.8595086 | 1.071342257 |
| homeostatic | 9dpa | 75.93298703 | 27.70471869 | 51.81885286 | -1.483058515 |
| homeostatic | 9dpa | 1357.692327 | 1726.97534 | 1542.333833 | 0.348681376 |
| homeostatic | 9dpa | 333.736308 | 1154.135267 | 743.9357874 | 1.790313501 |
| homeostatic | 9dpa | 1.039324985 | 249.4774172 | 125.2583711 | 7.907227917 |
| homeostatic | 9dpa | 245.6074225 | 172.5355043 | 209.0714634 | -0.505304576 |
| homeostatic | 9dpa | 3873.276161 | 5201.320462 | 4537.298312 | 0.425049202 |
| homeostatic | 9dpa | 121.6409002 | 225.2281647 | 173.4345324 | 0.888633069 |
| homeostatic | 9dpa | 17723.14623 | 23242.71152 | 20482.92887 | 0.391257693 |
| homeostatic | 9dpa | 104.163873 | 59.7830099 | 81.97344144 | -0.795846712 |
| homeostatic | 9dpa | 595.14523 | 366.035281 | 480.5902555 | -0.704750444 |

| | | | | | |
|---|---|---|---|---|---|
| homeostatic | 9dpa | 90.96888632 | 225.9337589 | 158.4513226 | 1.312782232 |
| homeostatic | 9dpa | 77.96972427 | 34.15370583 | 56.06171505 | -1.192813904 |
| homeostatic | 9dpa | 100.4655865 | 42.85860521 | 71.66209584 | -1.231908295 |
| homeostatic | 9dpa | 204.9022684 | 305.609873 | 255.2560707 | 0.578709724 |
| homeostatic | 9dpa | 31.27708548 | 84.3605432 | 57.81881434 | 1.425463879 |
| homeostatic | 9dpa | 520.749788 | 389.4649325 | 455.1073603 | -0.41795357 |
| homeostatic | 9dpa | 296.6283725 | 435.8047078 | 366.2165402 | 0.553154093 |
| homeostatic | 9dpa | 71.63073612 | 187.3849298 | 129.507833 | 1.394001426 |
| homeostatic | 9dpa | 131.0962142 | 197.3666453 | 164.2314298 | 0.587261738 |
| homeostatic | 9dpa | 2819.345695 | 2067.8668 | 2443.606248 | -0.447275966 |
| homeostatic | 9dpa | 6744.606842 | 4674.503783 | 5709.555313 | -0.528907278 |
| homeostatic | 9dpa | 1355.383141 | 1967.518751 | 1661.450946 | 0.538216381 |
| homeostatic | 9dpa | 3292.509066 | 5386.894086 | 4339.701576 | 0.710521931 |
| homeostatic | 9dpa | 0 | 46.32459462 | 23.16229731 | 7.922924506 |
| homeostatic | 9dpa | 640.3404957 | 233.9599932 | 437.1502445 | -1.454344044 |
| homeostatic | 9dpa | 1099.1226 | 1519.868085 | 1309.495342 | 0.467902769 |
| homeostatic | 9dpa | 1255.450101 | 1975.671504 | 1615.560802 | 0.653098816 |
| homeostatic | 9dpa | 1707.114701 | 2286.342973 | 1996.728837 | 0.422419367 |
| homeostatic | 9dpa | 220.0101594 | 127.4893392 | 173.7497493 | -0.786033084 |
| homeostatic | 9dpa | 152.4568754 | 232.8936973 | 192.6752864 | 0.607151261 |
| homeostatic | 9dpa | 150.6128234 | 276.7130792 | 213.6629513 | 0.880377876 |
| homeostatic | 9dpa | 24.53982268 | 0 | 12.26991134 | -7.149213156 |
| homeostatic | 9dpa | 149.671755 | 261.0282795 | 205.3500173 | 0.806802986 |
| homeostatic | 9dpa | 3889.579429 | 2294.651154 | 3092.115291 | -0.761677284 |
| homeostatic | 9dpa | 223.284426 | 404.8536953 | 314.0690607 | 0.858293999 |
| homeostatic | 9dpa | 521.8901409 | 925.3298651 | 723.610003 | 0.826947404 |
| homeostatic | 9dpa | 205.8101411 | 130.6323061 | 168.2212236 | -0.664752382 |
| homeostatic | 9dpa | 0 | 37.0235532 | 18.5117766 | 7.599635874 |
| homeostatic | 9dpa | 9925.679857 | 13859.68758 | 11892.68372 | 0.481842186 |
| homeostatic | 9dpa | 13.84531385 | 46.12140597 | 29.98335991 | 1.739128356 |
| homeostatic | 9dpa | 19.03042567 | 63.36587435 | 41.19815001 | 1.727919665 |
| homeostatic | 9dpa | 177.5526092 | 373.3951259 | 275.4738676 | 1.073619448 |
| homeostatic | 9dpa | 302.8997119 | 906.2189891 | 604.5593505 | 1.582344781 |
| homeostatic | 9dpa | 158.7267206 | 6.153223298 | 82.43997194 | -4.702023733 |
| homeostatic | 9dpa | 590.305612 | 836.4620865 | 713.3838493 | 0.506350919 |
| homeostatic | 9dpa | 755.2628469 | 615.711733 | 685.4872899 | -0.293839283 |
| homeostatic | 9dpa | 222.3226359 | 147.4293611 | 184.8759985 | -0.599143053 |
| homeostatic | 9dpa | 1799.498449 | 1186.831577 | 1493.165013 | -0.601725608 |
| homeostatic | 9dpa | 710.483443 | 517.5450716 | 614.0142573 | -0.45487986 |
| homeostatic | 9dpa | 480.3981451 | 703.5437712 | 591.9709582 | 0.549408022 |
| homeostatic | 9dpa | 5052.504344 | 7107.241217 | 6079.872781 | 0.492809189 |
| homeostatic | 9dpa | 85.22327476 | 170.443126 | 127.8332004 | 1.000703237 |
| homeostatic | 9dpa | 2015.526537 | 2502.087275 | 2258.806906 | 0.311888712 |
| homeostatic | 9dpa | 444.6537901 | 789.9780733 | 617.3159317 | 0.827180475 |
| homeostatic | 9dpa | 1125.509937 | 1500.802811 | 1313.156374 | 0.416533844 |

| | | | | | |
|---|---|---|---|---|---|
| homeostatic | 9dpa | 29.00393757 | 73.85843736 | 51.43118747 | 1.33473236 |
| homeostatic | 9dpa | 18.8211 | 50.85923889 | 34.84016945 | 1.437807119 |
| homeostatic | 9dpa | 117.3088979 | 47.23151133 | 82.27020464 | -1.319882755 |
| homeostatic | 9dpa | 722.3148243 | 474.487322 | 598.4010731 | -0.608913218 |
| homeostatic | 9dpa | 2329.060223 | 3459.031687 | 2894.045955 | 0.570480775 |
| homeostatic | 9dpa | 280.5263018 | 384.8529495 | 332.6896257 | 0.457749226 |
| homeostatic | 9dpa | 434.0277439 | 586.6105229 | 510.3191334 | 0.43799993 |
| homeostatic | 9dpa | 9.333574007 | 33.72528798 | 21.52943099 | 1.866834258 |
| homeostatic | 9dpa | 2.169682886 | 100.1732307 | 51.1714568 | 5.550633738 |
| homeostatic | 9dpa | 1127.801383 | 808.7485387 | 968.2749607 | -0.477535031 |
| homeostatic | 9dpa | 12827.71064 | 18523.56021 | 15675.63542 | 0.530298672 |
| homeostatic | 9dpa | 462.3363123 | 267.1083899 | 364.7223511 | -0.793553773 |
| homeostatic | 9dpa | 57.34031081 | 124.0756312 | 90.70797101 | 1.112232609 |
| homeostatic | 9dpa | 11.93632298 | 67.37301483 | 39.6546689 | 2.481089346 |
| homeostatic | 9dpa | 394.0422628 | 234.615303 | 314.3287829 | -0.753182451 |
| homeostatic | 9dpa | 323.9149282 | 227.5224105 | 275.7186694 | -0.515097556 |
| homeostatic | 9dpa | 5.360553208 | 56.21881412 | 30.78968366 | 3.377211964 |
| homeostatic | 9dpa | 422.4332016 | 163.6927729 | 293.0629873 | -1.3720987 |
| homeostatic | 9dpa | 772.6514718 | 1259.518704 | 1016.085088 | 0.705994258 |
| homeostatic | 9dpa | 1982.31897 | 1338.593078 | 1660.456024 | -0.567534597 |
| homeostatic | 9dpa | 2417.680475 | 1935.959043 | 2176.819759 | -0.321080767 |
| homeostatic | 9dpa | 854.2602221 | 1508.280202 | 1181.270212 | 0.821266639 |
| homeostatic | 9dpa | 162.559846 | 227.95827 | 195.259058 | 0.492351325 |
| homeostatic | 9dpa | 649.5884395 | 456.4433928 | 553.0159162 | -0.513556008 |
| homeostatic | 9dpa | 113.4493719 | 66.28227776 | 89.8658248 | -0.785555424 |
| homeostatic | 9dpa | 376.2335981 | 502.9009047 | 439.5672514 | 0.418325646 |
| homeostatic | 9dpa | 367.600896 | 1478.452499 | 923.0266974 | 2.008745523 |
| homeostatic | 9dpa | 329.7880536 | 169.9201785 | 249.854116 | -0.951976563 |
| homeostatic | 9dpa | 1171.302758 | 841.7351674 | 1006.518963 | -0.47615741 |
| homeostatic | 9dpa | 525.2018995 | 390.8027799 | 458.0023397 | -0.429138178 |
| homeostatic | 9dpa | 295.9416752 | 469.5800178 | 382.7608465 | 0.664863803 |
| homeostatic | 9dpa | 528.2941444 | 300.1963035 | 414.245224 | -0.815417794 |
| homeostatic | 9dpa | 911.3222714 | 1222.660823 | 1066.991547 | 0.426248664 |
| homeostatic | 9dpa | 590.2283211 | 431.0740738 | 510.6511975 | -0.45208923 |
| homeostatic | 9dpa | 433.5543437 | 769.009938 | 601.2821408 | 0.8277881 |
| homeostatic | 9dpa | 199.6786774 | 396.6436815 | 298.1611795 | 0.992458745 |
| homeostatic | 9dpa | 163.2677554 | 264.0232676 | 213.6455115 | 0.692645995 |
| homeostatic | 9dpa | 170.8707426 | 278.8083549 | 224.8395488 | 0.710994079 |
| homeostatic | 9dpa | 469.7944911 | 844.8931909 | 657.343841 | 0.848271386 |
| homeostatic | 9dpa | 120.8894339 | 267.8485513 | 194.3689926 | 1.15074087 |
| homeostatic | 9dpa | 186.6381036 | 594.3055666 | 390.4718351 | 1.668938942 |
| homeostatic | 9dpa | 47.8057151 | 148.6317979 | 98.2187565 | 1.637315005 |
| homeostatic | 9dpa | 237.0403313 | 121.0871323 | 179.0637318 | -0.974563845 |
| homeostatic | 9dpa | 372.7477336 | 199.3733714 | 286.0605525 | -0.904086177 |
| homeostatic | 9dpa | 213.2881262 | 311.1044286 | 262.1962774 | 0.542131789 |

| | | | | | |
|---|---|---|---|---|---|
| homeostatic | 9dpa | 1628.838655 | 1186.195794 | 1407.517225 | -0.457710302 |
| homeostatic | 9dpa | 122.1631936 | 59.47792405 | 90.82055884 | -1.049301517 |
| homeostatic | 9dpa | 50.4355812 | 183.8225077 | 117.1290445 | 1.864054191 |
| homeostatic | 9dpa | 39.77069812 | 157.7860997 | 98.77839889 | 1.989665766 |
| homeostatic | 9dpa | 1204.011706 | 1582.544977 | 1393.278342 | 0.394912081 |
| homeostatic | 9dpa | 4057.465201 | 5415.183633 | 4736.324417 | 0.416566055 |
| homeostatic | 9dpa | 801.7811008 | 195.014641 | 498.3978709 | -2.039902979 |
| homeostatic | 9dpa | 6123.531025 | 4491.038548 | 5307.284786 | -0.447841864 |
| homeostatic | 9dpa | 376.269033 | 225.7248378 | 300.9969354 | -0.741277089 |
| homeostatic | 9dpa | 268.4199703 | 182.9611745 | 225.6905724 | -0.554180971 |
| homeostatic | 9dpa | 92.87182657 | 41.40321335 | 67.13751996 | -1.177593382 |
| homeostatic | 9dpa | 281.7438462 | 382.5579128 | 332.1508795 | 0.43521146 |
| homeostatic | 9dpa | 176.1242034 | 103.3644081 | 139.7443058 | -0.76869749 |
| homeostatic | 9dpa | 330.9044335 | 208.4432297 | 269.6738316 | -0.665167191 |
| homeostatic | 9dpa | 454.1319695 | 868.0858786 | 661.108924 | 0.934975441 |
| homeostatic | 9dpa | 70.45765859 | 23.54789924 | 47.00277891 | -1.591757785 |
| homeostatic | 9dpa | 530.9597774 | 937.5271204 | 734.2434489 | 0.822162867 |
| homeostatic | 9dpa | 615.0193839 | 826.7151097 | 720.8672468 | 0.429060399 |
| homeostatic | 9dpa | 299.0846597 | 540.5150798 | 419.7998697 | 0.852091481 |
| homeostatic | 9dpa | 120.6889832 | 76.18932281 | 98.43915298 | -0.670795925 |
| homeostatic | 9dpa | 606.3764197 | 929.5257126 | 767.9510662 | 0.617727085 |
| homeostatic | 9dpa | 27.10273024 | 137.6229553 | 82.36284276 | 2.34770189 |
| homeostatic | 9dpa | 322.6178855 | 192.4968013 | 257.5573434 | -0.741305571 |
| homeostatic | 9dpa | 53.51772496 | 2.993087402 | 28.25540618 | -4.194910266 |
| homeostatic | 9dpa | 6.607463711 | 42.7412757 | 24.67436971 | 2.693281385 |
| homeostatic | 9dpa | 551.9873734 | 433.6131155 | 492.8002445 | -0.353154184 |
| homeostatic | 9dpa | 405.3861975 | 838.6401266 | 622.013162 | 1.04928047 |
| homeostatic | 9dpa | 2420.674717 | 1840.036508 | 2130.355612 | -0.397062833 |
| homeostatic | 9dpa | 63.20316856 | 140.9462733 | 102.0747209 | 1.153685532 |
| homeostatic | 9dpa | 1112.360055 | 1582.721358 | 1347.540707 | 0.510318878 |
| homeostatic | 9dpa | 237.7466449 | 342.0147019 | 289.8806734 | 0.528063926 |
| homeostatic | 9dpa | 167.9477725 | 53.83678492 | 110.8922787 | -1.651114585 |
| homeostatic | 9dpa | 3719.942956 | 2612.452023 | 3166.197489 | -0.510435254 |
| homeostatic | 9dpa | 672.2678096 | 515.5402165 | 593.9040131 | -0.383768354 |
| homeostatic | 9dpa | 179.9979337 | 273.5587783 | 226.778356 | 0.60203043 |
| homeostatic | 9dpa | 55.33273923 | 129.0528261 | 92.19278266 | 1.21461513 |
| homeostatic | 9dpa | 168.1363062 | 0 | 84.06815309 | -9.924301361 |
| homeostatic | 9dpa | 43.12900434 | 151.8175881 | 97.4732962 | 1.814553592 |
| homeostatic | 9dpa | 250.799765 | 134.5041098 | 192.6519374 | -0.892503741 |
| homeostatic | 9dpa | 278.8224262 | 417.693003 | 348.2577146 | 0.588895486 |
| homeostatic | 9dpa | 25856.83346 | 42913.29869 | 34385.06608 | 0.730941213 |
| homeostatic | 9dpa | 103.7888187 | 57.14053674 | 80.46467773 | -0.856877804 |
| homeostatic | 9dpa | 1.889710425 | 71.08127895 | 36.48549469 | 5.254859934 |
| homeostatic | 9dpa | 1554.677744 | 1894.433748 | 1724.555746 | 0.286508968 |
| homeostatic | 9dpa | 177.2030563 | 0 | 88.60152817 | -10.00002675 |

| | | | | | |
|---|---|---|---|---|---|
| homeostatic | 9dpa | 1057.081838 | 1440.827408 | 1248.954623 | 0.447687944 |
| homeostatic | 9dpa | 1187.275688 | 1549.007191 | 1368.14144 | 0.383559013 |
| homeostatic | 9dpa | 766.932995 | 1045.167534 | 906.0502647 | 0.447900875 |
| homeostatic | 9dpa | 337.3072654 | 231.5358897 | 284.4215776 | -0.552590066 |
| homeostatic | 9dpa | 16.91476587 | 52.14398916 | 34.52937752 | 1.634892683 |
| homeostatic | 9dpa | 164.6358526 | 281.5740277 | 223.1049401 | 0.775450295 |
| homeostatic | 9dpa | 1282.811306 | 2090.905894 | 1686.8586 | 0.704445706 |
| homeostatic | 9dpa | 806.2724636 | 1221.172379 | 1013.722421 | 0.600633596 |
| homeostatic | 9dpa | 461.3151277 | 601.479085 | 531.3971063 | 0.380924497 |
| homeostatic | 9dpa | 1703.22807 | 1206.894481 | 1455.061275 | -0.496588818 |
| homeostatic | 9dpa | 172.0765465 | 0 | 86.03827326 | -9.957700386 |
| homeostatic | 9dpa | 222.5574128 | 112.1611 | 167.3592564 | -0.990288835 |
| homeostatic | 9dpa | 489.9840518 | 368.0839838 | 429.0340178 | -0.411610213 |
| homeostatic | 9dpa | 219.3552229 | 138.0644014 | 178.7098121 | -0.675972213 |
| homeostatic | 9dpa | 30.85291537 | 99.55836742 | 65.2056414 | 1.696859019 |
| homeostatic | 9dpa | 309.2276817 | 739.6424878 | 524.4350848 | 1.257747514 |
| homeostatic | 9dpa | 348.851697 | 470.9020364 | 409.8768667 | 0.436204396 |
| homeostatic | 9dpa | 118.0849051 | 59.70580055 | 88.89535282 | -0.990391872 |
| homeostatic | 9dpa | 166.3506866 | 5.515914027 | 85.93330031 | -4.913325133 |
| homeostatic | 9dpa | 256.8212046 | 130.8550715 | 193.838138 | -0.974603448 |
| homeostatic | 9dpa | 156.0593038 | 258.0750671 | 207.0671854 | 0.720099344 |
| homeostatic | 9dpa | 676.6565729 | 359.8371528 | 518.2468629 | -0.91269996 |
| homeostatic | 9dpa | 142.1908381 | 72.74234038 | 107.4665892 | -0.977402344 |
| homeostatic | 9dpa | 347.6109837 | 638.9786667 | 493.2948252 | 0.876384157 |
| homeostatic | 9dpa | 210.0526654 | 120.7867443 | 165.4197048 | -0.805659687 |
| homeostatic | 9dpa | 92.80896572 | 151.3846424 | 122.096804 | 0.713992577 |
| homeostatic | 9dpa | 243.5527289 | 391.1803437 | 317.3665363 | 0.679130275 |
| homeostatic | 9dpa | 159.4870369 | 272.0667938 | 215.7769153 | 0.767068411 |
| homeostatic | 9dpa | 384.5655706 | 516.229758 | 450.3976643 | 0.425811792 |
| homeostatic | 9dpa | 192.1773568 | 416.7753211 | 304.4763389 | 1.118330222 |
| homeostatic | 9dpa | 97.80194988 | 45.79926956 | 71.80060972 | -1.086188634 |
| homeostatic | 9dpa | 824.8346226 | 1443.959668 | 1134.397145 | 0.807630789 |
| homeostatic | 9dpa | 136.0066485 | 212.1284961 | 174.0675723 | 0.632691168 |
| homeostatic | 9dpa | 160.6542486 | 356.2117117 | 258.4329801 | 1.144969818 |
| homeostatic | 9dpa | 50.24991232 | 95.39993853 | 72.82492542 | 0.913126164 |
| homeostatic | 9dpa | 203.7052358 | 286.5666022 | 245.135919 | 0.499648249 |
| homeostatic | 9dpa | 14.50005846 | 65.15330345 | 39.82668096 | 2.171958768 |
| homeostatic | 9dpa | 330.094201 | 568.2032632 | 449.1487321 | 0.781216597 |
| homeostatic | 9dpa | 57.53536638 | 116.2798911 | 86.90762876 | 1.021460649 |
| homeostatic | 9dpa | 513.9034295 | 198.9340735 | 356.4187515 | -1.371336701 |
| homeostatic | 9dpa | 11826.19202 | 9104.020868 | 10465.10644 | -0.377265446 |
| homeostatic | 9dpa | 238.3170216 | 156.7573565 | 197.537189 | -0.609974868 |
| homeostatic | 9dpa | 518.4741827 | 688.1385287 | 603.3063557 | 0.413147884 |
| homeostatic | 9dpa | 11.04630818 | 53.40373713 | 32.22502266 | 2.282044311 |
| homeostatic | 9dpa | 1.82192566 | 26.64391886 | 14.23292226 | 3.887057288 |

| | | | | | |
|---|---|---|---|---|---|
| homeostatic | 9dpa | 267.5064322 | 166.3499676 | 216.9281999 | -0.691250257 |
| homeostatic | 9dpa | 286.9068015 | 436.1911318 | 361.5489667 | 0.605310096 |
| homeostatic | 9dpa | 92.24920748 | 160.7716611 | 126.5104343 | 0.79616187 |
| homeostatic | 9dpa | 223.3804016 | 134.9852282 | 179.1828149 | -0.72701945 |
| homeostatic | 9dpa | 3576.767284 | 4391.662462 | 3984.214873 | 0.297005822 |
| homeostatic | 9dpa | 2363.548015 | 3103.465817 | 2733.506916 | 0.393251757 |
| homeostatic | 9dpa | 60.31808345 | 296.3160038 | 178.3170436 | 2.295521576 |
| homeostatic | 9dpa | 320.1339095 | 207.1374534 | 263.6356814 | -0.627277588 |
| homeostatic | 9dpa | 333.3308035 | 486.2871439 | 409.8089737 | 0.543474426 |
| homeostatic | 9dpa | 453.7479906 | 608.6489201 | 531.1984554 | 0.426918273 |
| homeostatic | 9dpa | 344.4779176 | 906.69004 | 625.5839788 | 1.395574593 |
| homeostatic | 9dpa | 22.23969706 | 64.97819385 | 43.60894545 | 1.541770249 |
| homeostatic | 9dpa | 8.702081897 | 69.97875993 | 39.34042091 | 3.014836346 |
| homeostatic | 9dpa | 1704.953301 | 1320.560013 | 1512.756657 | -0.369122726 |
| homeostatic | 9dpa | 12243.99182 | 14330.55129 | 13287.27155 | 0.22710813 |
| homeostatic | 9dpa | 603.1588277 | 407.0890959 | 505.1239618 | -0.572406573 |
| homeostatic | 9dpa | 2814.113499 | 3554.241055 | 3184.177277 | 0.337792301 |
| homeostatic | 9dpa | 594.3413827 | 882.9300776 | 738.6357302 | 0.572461128 |
| homeostatic | 9dpa | 258.05184 | 94.01266854 | 176.0322543 | -1.463709378 |
| homeostatic | 9dpa | 317.2668417 | 38.93570989 | 178.1012758 | -3.036728933 |
| homeostatic | 9dpa | 206.7208799 | 118.5517561 | 162.636318 | -0.797812476 |
| homeostatic | 9dpa | 160.1676067 | 0 | 80.08380336 | -9.854059469 |
| homeostatic | 9dpa | 211.238659 | 331.5118408 | 271.3752499 | 0.653308554 |
| homeostatic | 9dpa | 29.44448647 | 67.00698835 | 48.22573741 | 1.178733316 |
| homeostatic | 9dpa | 88.85994111 | 275.9261376 | 182.3930394 | 1.638917227 |
| homeostatic | 9dpa | 172.2501457 | 97.86490244 | 135.0575241 | -0.817289306 |
| homeostatic | 9dpa | 21.02685511 | 70.90149705 | 45.96417608 | 1.752045908 |
| homeostatic | 9dpa | 1803.175991 | 2477.228386 | 2140.202189 | 0.458535326 |
| homeostatic | 9dpa | 113.0680641 | 213.7183356 | 163.3931998 | 0.922288266 |
| homeostatic | 9dpa | 801.3169147 | 1272.128516 | 1036.722715 | 0.666649932 |
| homeostatic | 9dpa | 49.45663589 | 134.7289281 | 92.09278201 | 1.451153057 |
| homeostatic | 9dpa | 2.375040846 | 36.49012897 | 19.43258491 | 3.956190409 |
| homeostatic | 9dpa | 515.5808888 | 720.3380497 | 617.9594692 | 0.485535185 |
| homeostatic | 9dpa | 754.5022311 | 483.0954259 | 618.7988285 | -0.642924015 |
| homeostatic | 9dpa | 110.5848543 | 231.8447467 | 171.2148005 | 1.066744052 |
| homeostatic | 9dpa | 7174.13491 | 9349.820066 | 8261.977488 | 0.382160796 |
| homeostatic | 9dpa | 948.2460794 | 659.2417604 | 803.7439199 | -0.52773921 |
| homeostatic | 9dpa | 1377.189386 | 1090.874865 | 1234.032125 | -0.33727979 |
| homeostatic | 9dpa | 7.37495453 | 39.86554482 | 23.62024967 | 2.444391895 |
| homeostatic | 9dpa | 189.2517807 | 273.1454101 | 231.1985954 | 0.527260021 |
| homeostatic | 9dpa | 0 | 28.88867301 | 14.4443365 | 7.239905745 |
| homeostatic | 9dpa | 709.0374747 | 541.4296032 | 625.2335389 | -0.388902962 |
| homeostatic | 9dpa | 1799.476519 | 1543.340569 | 1671.408544 | -0.224462543 |
| homeostatic | 9dpa | 284.6296171 | 486.9288762 | 385.7792466 | 0.775217211 |
| homeostatic | 9dpa | 37740.43787 | 61161.28803 | 49450.86295 | 0.696525575 |

| | | | | | |
| --- | --- | --- | --- | --- | --- |
| homeostatic | 9dpa | 1219.212175 | 1627.119334 | 1423.165755 | 0.41734555 |
| homeostatic | 9dpa | 160.1473451 | 290.1705511 | 225.1589481 | 0.857480968 |
| homeostatic | 9dpa | 1428.82702 | 1702.581238 | 1565.704129 | 0.253810029 |
| homeostatic | 9dpa | 49091.30409 | 63080.55012 | 56085.92711 | 0.361772794 |
| homeostatic | 9dpa | 823.8169176 | 1007.252659 | 915.5347882 | 0.291125585 |
| homeostatic | 9dpa | 887.8365301 | 1292.923322 | 1090.379926 | 0.542731909 |
| homeostatic | 9dpa | 405.181591 | 293.6285212 | 349.4050561 | -0.469441771 |
| homeostatic | 9dpa | 31284.16364 | 37249.75763 | 34266.96063 | 0.251874691 |
| homeostatic | 9dpa | 73.91089761 | 138.1686087 | 106.0397531 | 0.902177545 |
| homeostatic | 9dpa | 323.7421193 | 496.8734078 | 410.3077635 | 0.613696882 |
| homeostatic | 9dpa | 600.5878281 | 484.0765226 | 542.3321753 | -0.309184731 |
| homeostatic | 9dpa | 2875.701025 | 4215.619179 | 3545.660102 | 0.552135118 |
| homeostatic | 9dpa | 54.26924274 | 22.65198209 | 38.46061242 | -1.280646778 |
| homeostatic | 9dpa | 1731.316976 | 2605.870206 | 2168.593591 | 0.590700219 |
| homeostatic | 9dpa | 2693.548186 | 3843.855495 | 3268.701841 | 0.513717713 |
| homeostatic | 9dpa | 73.70789326 | 31.66647039 | 52.68718183 | -1.193569469 |
| homeostatic | 9dpa | 3424.522279 | 4207.075551 | 3815.798915 | 0.297398424 |
| homeostatic | 9dpa | 3770.539686 | 4840.787288 | 4305.663487 | 0.361082463 |
| homeostatic | 9dpa | 0 | 169.3837121 | 84.69185607 | 9.794124003 |
| homeostatic | 9dpa | 0 | 169.3837121 | 84.69185607 | 9.794124003 |
| homeostatic | 9dpa | 3187.500553 | 5551.933384 | 4369.716969 | 0.800749824 |
| homeostatic | 9dpa | 476.4655625 | 665.2200222 | 570.8427924 | 0.479614437 |
| homeostatic | 9dpa | 1999.376592 | 2601.718498 | 2300.547545 | 0.380637429 |
| homeostatic | 9dpa | 49.54797394 | 1.262326826 | 25.40515038 | -5.239641675 |
| homeostatic | 9dpa | 81.91290533 | 45.35316829 | 63.63303681 | -0.848224061 |
| homeostatic | 9dpa | 142.5927866 | 0 | 71.29639329 | -9.686436462 |
| homeostatic | 9dpa | 2518.538953 | 3522.041602 | 3020.290277 | 0.483154527 |
| homeostatic | 9dpa | 10.50805794 | 53.30213075 | 31.90509435 | 2.356132872 |
| homeostatic | 9dpa | 832.5419812 | 1716.981269 | 1274.761625 | 1.045236877 |
| homeostatic | 9dpa | 123.2337309 | 388.9652019 | 256.0994664 | 1.656847659 |
| homeostatic | 9dpa | 1196.752101 | 1570.348892 | 1383.550497 | 0.39184926 |
| homeostatic | 9dpa | 1181.237439 | 1623.183739 | 1402.210589 | 0.460893947 |
| homeostatic | 9dpa | 152.2936197 | 87.52337609 | 119.9084979 | -0.811572143 |
| homeostatic | 9dpa | 9.648347342 | 47.80357 | 28.72595867 | 2.31591739 |
| homeostatic | 9dpa | 461.8573765 | 603.5826951 | 532.7200358 | 0.388035502 |
| homeostatic | 9dpa | 1549.900374 | 947.1348867 | 1248.51763 | -0.710406296 |
| homeostatic | 9dpa | 94.76672201 | 152.5045529 | 123.6356375 | 0.692901071 |
| homeostatic | 9dpa | 620.6496672 | 463.4412911 | 542.0454791 | -0.423398411 |
| homeostatic | 9dpa | 2805.3522 | 3402.325573 | 3103.838886 | 0.278457626 |
| homeostatic | 9dpa | 137.0398515 | 0 | 68.51992577 | -9.629221239 |
| homeostatic | 9dpa | 211.0236246 | 312.2780759 | 261.6508502 | 0.569410976 |
| homeostatic | 9dpa | 39.96636673 | 7.771028594 | 23.86869766 | -2.392989907 |
| homeostatic | 9dpa | 326.0088284 | 141.7354201 | 233.8721243 | -1.209978816 |
| homeostatic | 9dpa | 686.8316251 | 938.4711047 | 812.6513649 | 0.450676278 |
| homeostatic | 9dpa | 351.4978105 | 543.4566708 | 447.4772406 | 0.632148591 |

| | | | | | |
|---|---|---|---|---|---|
| homeostatic | 9dpa | 313.7138905 | 553.6172416 | 433.665566 | 0.82009073 |
| homeostatic | 9dpa | 654.5992747 | 476.9031922 | 565.7512335 | -0.45165181 |
| homeostatic | 9dpa | 254.622976 | 327.7482623 | 291.1856191 | 0.366120161 |
| homeostatic | 9dpa | 34.43873192 | 84.97530216 | 59.70701704 | 1.304797632 |
| homeostatic | 9dpa | 2569.97097 | 1886.083773 | 2228.027371 | -0.446486888 |
| homeostatic | 9dpa | 243.8375575 | 329.4139649 | 286.6257612 | 0.435304737 |
| homeostatic | 9dpa | 157.2504675 | 0 | 78.62523373 | -9.827611391 |
| homeostatic | 9dpa | 1098.294926 | 1480.930573 | 1289.612749 | 0.431526379 |
| homeostatic | 9dpa | 2623.095877 | 1958.530204 | 2290.813041 | -0.422606396 |
| homeostatic | 9dpa | 7193.779205 | 8858.419516 | 8026.099361 | 0.300816254 |
| homeostatic | 9dpa | 2866.970366 | 3487.753642 | 3177.362004 | 0.282304688 |
| homeostatic | 9dpa | 97.95033913 | 42.82054266 | 70.38544089 | -1.195463236 |
| homeostatic | 9dpa | 247.5318308 | 168.9234484 | 208.2276396 | -0.539323894 |
| homeostatic | 9dpa | 97.4273239 | 186.1503413 | 141.7888326 | 0.938236478 |
| homeostatic | 9dpa | 52721.98991 | 32564.9648 | 42643.47736 | -0.695069115 |
| homeostatic | 9dpa | 90.7948441 | 258.0052626 | 174.4000534 | 1.510220304 |
| homeostatic | 9dpa | 8987.911973 | 10669.07629 | 9828.49413 | 0.247739609 |
| homeostatic | 9dpa | 574.6659116 | 360.5786459 | 467.6222787 | -0.668525004 |
| homeostatic | 9dpa | 3289.414652 | 2242.647481 | 2766.031067 | -0.553243934 |
| homeostatic | 9dpa | 671.5366488 | 941.1753508 | 806.3559998 | 0.48766541 |
| homeostatic | 9dpa | 801.2980879 | 1074.693223 | 937.9956554 | 0.426666815 |
| homeostatic | 9dpa | 308.3304916 | 404.4287768 | 356.3796342 | 0.397551176 |
| homeostatic | 9dpa | 83.95653053 | 46.01326397 | 64.98489725 | -0.876464315 |
| homeostatic | 9dpa | 151.9954631 | 0 | 75.99773156 | -9.778787809 |
| homeostatic | 9dpa | 1177.173491 | 1427.132885 | 1302.153188 | 0.280275142 |
| homeostatic | 9dpa | 40.76173084 | 6.257936009 | 23.50983342 | -2.650880082 |
| homeostatic | 9dpa | 187.9858933 | 342.5672494 | 265.2765713 | 0.865825188 |
| homeostatic | 9dpa | 259.6527916 | 389.0934029 | 324.3730972 | 0.580882178 |
| homeostatic | 9dpa | 585.9107231 | 852.9851688 | 719.4479459 | 0.545191382 |
| homeostatic | 9dpa | 347.9426634 | 266.8154248 | 307.3790441 | -0.386851614 |
| homeostatic | 9dpa | 1299.471517 | 2026.123568 | 1662.797542 | 0.640793528 |
| homeostatic | 9dpa | 0 | 154.3687213 | 77.18436064 | 9.659885138 |
| homeostatic | 9dpa | 569.063435 | 283.8758321 | 426.4696335 | -1.002302705 |
| homeostatic | 9dpa | 1626.444747 | 2660.521398 | 2143.483073 | 0.710577809 |
| homeostatic | 9dpa | 349.7672792 | 518.141775 | 433.9545271 | 0.56852005 |
| homeostatic | 9dpa | 2.721713405 | 32.47865728 | 17.60018534 | 3.611398861 |
| homeostatic | 9dpa | 239.4871176 | 429.7462736 | 334.6166956 | 0.847450677 |
| homeostatic | 9dpa | 536.7110757 | 819.9448009 | 678.3279383 | 0.614428602 |
| homeostatic | 9dpa | 227.751448 | 325.107742 | 276.429595 | 0.513746796 |
| homeostatic | 9dpa | 121.1646078 | 33.69730156 | 77.43095468 | -1.850564178 |
| homeostatic | 9dpa | 252.7641217 | 162.4038161 | 207.5839689 | -0.648060863 |
| homeostatic | 9dpa | 160.9830895 | 255.3858311 | 208.1844603 | 0.671966981 |
| homeostatic | 9dpa | 215.2297 | 145.5533581 | 180.3915291 | -0.553533211 |
| homeostatic | 9dpa | 1118.199111 | 761.146885 | 939.6729982 | -0.557761455 |
| homeostatic | 9dpa | 85.1071461 | 41.62259946 | 63.36487278 | -1.031143965 |

| | | | | | |
|---|---|---|---|---|---|
| homeostatic | 9dpa | 342.4841042 | 114.4979449 | 228.4910246 | -1.57266985 |
| homeostatic | 9dpa | 280.3018821 | 415.6926312 | 347.9972566 | 0.57235426 |
| homeostatic | 9dpa | 71.09874373 | 31.23553423 | 51.16713898 | -1.186018816 |
| homeostatic | 9dpa | 43.58656215 | 98.58460666 | 71.08558441 | 1.18791997 |
| homeostatic | 9dpa | 1.334162392 | 37.97084367 | 19.65250303 | 4.848110928 |
| homeostatic | 9dpa | 491.1070644 | 353.8492244 | 422.4781444 | -0.476924952 |
| homeostatic | 9dpa | 2425.299753 | 1765.255647 | 2095.2777 | -0.459041398 |
| homeostatic | 9dpa | 149.3682503 | 220.2904373 | 184.8293438 | 0.562690368 |
| homeostatic | 9dpa | 1775.277118 | 2366.320502 | 2070.79881 | 0.415906617 |
| homeostatic | 9dpa | 476.4301143 | 339.6137633 | 408.0219388 | -0.491025991 |
| homeostatic | 9dpa | 213.1686553 | 336.6561006 | 274.912378 | 0.659481321 |
| homeostatic | 9dpa | 89.04639682 | 41.07296423 | 65.05968052 | -1.11191643 |
| homeostatic | 9dpa | 137.4608156 | 259.0274952 | 198.2441554 | 0.911126742 |
| homeostatic | 9dpa | 720.3973554 | 1311.482686 | 1015.940021 | 0.863556063 |
| homeostatic | 9dpa | 56.97664077 | 0.761427051 | 28.86903391 | -6.282663103 |
| homeostatic | 9dpa | 490.0131244 | 690.1791187 | 590.0961216 | 0.492747824 |
| homeostatic | 9dpa | 47.03374621 | 95.9126123 | 71.47317925 | 1.039745333 |
| homeostatic | 9dpa | 140.401301 | 82.43251157 | 111.4169063 | -0.772497866 |
| homeostatic | 9dpa | 0 | 197.1693585 | 98.58467924 | 10.01290049 |
| homeostatic | 9dpa | 289.5831521 | 198.6997104 | 244.1414312 | -0.550636754 |
| homeostatic | 9dpa | 985.6349032 | 700.3626446 | 842.9987739 | -0.496765027 |
| homeostatic | 9dpa | 930.4187465 | 687.5254842 | 808.9721153 | -0.438100346 |
| homeostatic | 9dpa | 198.2004668 | 139.3793137 | 168.7898902 | -0.511882882 |
| homeostatic | 9dpa | 5902.891205 | 12347.74525 | 9125.318228 | 1.0647876 |
| homeostatic | 9dpa | 152.6147368 | 103.3886351 | 128.001686 | -0.571513077 |
| homeostatic | 9dpa | 2470.889904 | 2895.753581 | 2683.321743 | 0.228879329 |
| homeostatic | 9dpa | 75.01829472 | 122.3970297 | 98.70766222 | 0.704115999 |
| homeostatic | 9dpa | 791.6522405 | 1152.392817 | 972.022529 | 0.543659616 |
| homeostatic | 9dpa | 33.24517041 | 91.56821897 | 62.40669469 | 1.470064804 |
| homeostatic | 9dpa | 90.53361128 | 38.54620642 | 64.53990885 | -1.208935887 |
| homeostatic | 9dpa | 35.75714998 | 78.91706313 | 57.33710656 | 1.149099261 |
| homeostatic | 9dpa | 123.8140514 | 72.55190728 | 98.18297932 | -0.770735824 |
| homeostatic | 9dpa | 136.6714066 | 197.0022121 | 166.8368093 | 0.526830146 |
| homeostatic | 9dpa | 1885.280134 | 2374.686373 | 2129.983253 | 0.332014017 |
| homeostatic | 9dpa | 586.670346 | 1288.327548 | 937.4989469 | 1.135758112 |
| homeostatic | 9dpa | 0 | 154.8689903 | 77.43449513 | 9.664850752 |
| homeostatic | 9dpa | 249.2051391 | 535.9643202 | 392.5847297 | 1.106070046 |
| homeostatic | 9dpa | 524.7621952 | 362.8029496 | 443.7825724 | -0.537667144 |
| homeostatic | 9dpa | 131.4595731 | 69.47854026 | 100.4690567 | -0.928871999 |
| homeostatic | 9dpa | 656.7970137 | 1163.69372 | 910.245367 | 0.8267626 |
| homeostatic | 9dpa | 269.0369933 | 437.4227089 | 353.2298511 | 0.704334899 |
| homeostatic | 9dpa | 46.77834865 | 198.2207073 | 122.499528 | 2.077637297 |
| homeostatic | 9dpa | 287.3499748 | 202.54748 | 244.9487274 | -0.499330478 |
| homeostatic | 9dpa | 297.08458 | 716.6827791 | 506.8836796 | 1.268930943 |
| homeostatic | 9dpa | 23.81997105 | 208.8321558 | 116.3260634 | 3.12804641 |

| | | | | | |
|---|---|---|---|---|---|
| homeostatic | 9dpa | 198.1209755 | 78.89651555 | 138.5087455 | -1.332709431 |
| homeostatic | 9dpa | 299.9820576 | 188.1648802 | 244.0734689 | -0.680648474 |
| homeostatic | 9dpa | 1279.502801 | 951.1758392 | 1115.33932 | -0.427173912 |
| homeostatic | 9dpa | 702.5662106 | 519.983373 | 611.2747918 | -0.436653999 |
| homeostatic | 9dpa | 888.8331158 | 548.6235293 | 718.7283225 | -0.692985614 |
| homeostatic | 9dpa | 222.1654924 | 348.3365832 | 285.2510378 | 0.647719807 |
| homeostatic | 9dpa | 100.9982392 | 27.39261045 | 64.19542481 | -1.886840762 |
| homeostatic | 9dpa | 4785.534971 | 2781.144134 | 3783.339552 | -0.783181085 |
| homeostatic | 9dpa | 289.7604849 | 157.0113146 | 223.3858998 | -0.889113085 |
| homeostatic | 9dpa | 751.316331 | 1115.865976 | 933.5911536 | 0.572599092 |
| homeostatic | 9dpa | 302.9478795 | 210.0079957 | 256.4779376 | -0.529629278 |
| homeostatic | 9dpa | 68.56774964 | 212.6078589 | 140.5878043 | 1.627368496 |
| homeostatic | 9dpa | 1012.236529 | 2082.098174 | 1547.167352 | 1.041013386 |
| homeostatic | 9dpa | 828.8484543 | 973.9307057 | 901.38958 | 0.23751895 |
| homeostatic | 9dpa | 773.2929571 | 903.1808333 | 838.2368952 | 0.222087808 |
| homeostatic | 9dpa | 152.0414995 | 245.7233904 | 198.8824449 | 0.699083268 |
| homeostatic | 9dpa | 1219.388176 | 1433.135879 | 1326.262028 | 0.230979593 |
| homeostatic | 9dpa | 881.9583375 | 1248.637002 | 1065.29767 | 0.501772103 |
| homeostatic | 9dpa | 122.371819 | 264.6252272 | 193.4985231 | 1.113552344 |
| homeostatic | 9dpa | 127.0514191 | 7.749483307 | 67.40045121 | -4.038036766 |
| homeostatic | 9dpa | 920.8754126 | 674.9480032 | 797.9117079 | -0.450261999 |
| homeostatic | 9dpa | 89.16529543 | 9.628729393 | 49.39701241 | -3.220544579 |
| homeostatic | 9dpa | 2854.237169 | 3608.735104 | 3231.486136 | 0.339130513 |
| homeostatic | 9dpa | 76.75820755 | 32.73526173 | 54.74673464 | -1.231256824 |
| homeostatic | 9dpa | 91.86496504 | 155.7704677 | 123.8177164 | 0.75917207 |
| homeostatic | 9dpa | 284.831197 | 595.6596469 | 440.245422 | 1.066212745 |
| homeostatic | 9dpa | 105.4514301 | 49.27368928 | 77.3625597 | -1.110729285 |
| homeostatic | 9dpa | 280.6628495 | 149.2013614 | 214.9321055 | -0.921163344 |
| homeostatic | 9dpa | 284.572587 | 207.4839009 | 246.0282439 | -0.456555825 |
| homeostatic | 9dpa | 672.2512875 | 1586.497018 | 1129.374153 | 1.239308329 |
| homeostatic | 9dpa | 17.42222016 | 58.25989892 | 37.84105954 | 1.742162205 |
| homeostatic | 9dpa | 99.79489153 | 238.6059777 | 169.2004346 | 1.255757651 |
| homeostatic | 9dpa | 949.6308927 | 651.9689833 | 800.799938 | -0.544981991 |
| homeostatic | 9dpa | 215.1828678 | 1478.294299 | 846.7385836 | 2.780732957 |
| homeostatic | 9dpa | 707.520077 | 502.9794221 | 605.2497496 | -0.492101446 |
| homeostatic | 9dpa | 2655.613871 | 3662.640602 | 3159.127236 | 0.46431662 |
| homeostatic | 9dpa | 99.12445405 | 56.32839782 | 77.72642594 | -0.809136125 |
| homeostatic | 9dpa | 383.201515 | 638.3732046 | 510.7873598 | 0.735636428 |
| homeostatic | 9dpa | 525.7477297 | 741.7928949 | 633.7703123 | 0.49654631 |
| homeostatic | 9dpa | 108.5906467 | 184.5858823 | 146.5882645 | 0.76630979 |
| homeostatic | 9dpa | 1805.158686 | 1347.49165 | 1576.325168 | -0.420969665 |
| homeostatic | 9dpa | 720.528401 | 1019.845994 | 870.1871976 | 0.502419188 |
| homeostatic | 9dpa | 378.8385729 | 216.7005476 | 297.7695603 | -0.806053146 |
| homeostatic | 9dpa | 192.1872195 | 137.0168173 | 164.6020184 | -0.489176907 |
| homeostatic | 9dpa | 102.2957507 | 42.23622976 | 72.26599023 | -1.287291261 |

| | | | | | |
|---|---|---|---|---|---|
| homeostatic | 9dpa | 401.4012339 | 245.8911387 | 323.6461863 | -0.708409365 |
| homeostatic | 9dpa | 508.9963894 | 254.3966606 | 381.696525 | -1.002915636 |
| homeostatic | 9dpa | 208.8928501 | 1093.717343 | 651.3050965 | 2.388623089 |
| homeostatic | 9dpa | 2076.817156 | 2648.661205 | 2362.739181 | 0.35211303 |
| homeostatic | 9dpa | 511.0389571 | 926.5825368 | 718.8107469 | 0.85907298 |
| homeostatic | 9dpa | 575.6288584 | 891.5185386 | 733.5736985 | 0.63059931 |
| homeostatic | 9dpa | 7475.659775 | 6022.10345 | 6748.881613 | -0.311698859 |
| homeostatic | 9dpa | 124.9154093 | 203.0015706 | 163.95849 | 0.708270853 |
| homeostatic | 9dpa | 109.9544059 | 270.6568655 | 190.3056357 | 1.302491612 |
| homeostatic | 9dpa | 31.50446421 | 103.3124926 | 67.40847841 | 1.712166916 |
| homeostatic | 9dpa | 166.4118944 | 367.752179 | 267.0820367 | 1.143502841 |
| homeostatic | 9dpa | 2703.94234 | 3315.183074 | 3009.562707 | 0.293499124 |
| homeostatic | 9dpa | 1300.900996 | 1897.398415 | 1599.149706 | 0.545001058 |
| homeostatic | 9dpa | 108.156513 | 0 | 54.07825652 | -9.287715666 |
| homeostatic | 9dpa | 231.5363661 | 333.4116172 | 282.4739917 | 0.525573222 |
| homeostatic | 9dpa | 13156.9097 | 15698.48935 | 14427.69952 | 0.255064842 |
| homeostatic | 9dpa | 9913.69304 | 13198.301 | 11555.99702 | 0.413120354 |
| homeostatic | 9dpa | 111.5802332 | 0 | 55.79011658 | -9.332957618 |
| homeostatic | 9dpa | 82.24267207 | 44.25441412 | 63.24854309 | -0.901153674 |
| homeostatic | 9dpa | 241.3765759 | 536.0983761 | 388.737476 | 1.150814843 |
| homeostatic | 9dpa | 260.2741328 | 467.1703071 | 363.7222199 | 0.844692052 |
| homeostatic | 9dpa | 194.1977021 | 395.0960731 | 294.6468876 | 1.02538709 |
| homeostatic | 9dpa | 219.0009014 | 149.7525455 | 184.3767234 | -0.545301629 |
| homeostatic | 9dpa | 810.1276688 | 1096.804177 | 953.465923 | 0.438124795 |
| homeostatic | 9dpa | 179.5919646 | 115.9178866 | 147.7549256 | -0.636642482 |
| homeostatic | 9dpa | 19763.11977 | 26437.34053 | 23100.23015 | 0.419871084 |
| homeostatic | 9dpa | 113.680747 | 0 | 56.84037352 | -9.359707921 |
| homeostatic | 9dpa | 122.8004675 | 208.6809674 | 165.7407175 | 0.76126798 |
| homeostatic | 9dpa | 0 | 149.6520021 | 74.82600104 | 9.615033574 |
| homeostatic | 9dpa | 1581.20018 | 2098.946894 | 1840.073537 | 0.40999509 |
| homeostatic | 9dpa | 285.2052345 | 483.5210068 | 384.3631206 | 0.763047317 |
| homeostatic | 9dpa | 206.4329602 | 277.1720109 | 241.8024855 | 0.420686048 |
| homeostatic | 9dpa | 794.7189475 | 1039.29247 | 917.0057088 | 0.387470661 |
| homeostatic | 9dpa | 145.7699275 | 68.58368343 | 107.1768055 | -1.086600643 |
| homeostatic | 9dpa | 187.8863603 | 344.516241 | 266.2013007 | 0.874775328 |
| homeostatic | 9dpa | 41.40242642 | 216.5964924 | 128.9994594 | 2.384561584 |
| homeostatic | 9dpa | 911.5170054 | 453.9617954 | 682.7394004 | -1.007688022 |
| homeostatic | 9dpa | 252.9918263 | 164.3332838 | 208.6625551 | -0.61525224 |
| homeostatic | 9dpa | 0 | 158.4020303 | 79.20101515 | 9.696948531 |
| homeostatic | 9dpa | 1192.294852 | 821.5359291 | 1006.915391 | -0.536359531 |
| homeostatic | 9dpa | 364.3336968 | 449.1158112 | 406.724754 | 0.307555004 |
| homeostatic | 9dpa | 1239.097972 | 2313.541181 | 1776.319577 | 0.901220141 |
| homeostatic | 9dpa | 83.60165468 | 45.87542648 | 64.73854058 | -0.854848537 |
| homeostatic | 9dpa | 251.2318852 | 104.4156417 | 177.8237634 | -1.277131376 |
| homeostatic | 9dpa | 788.2689478 | 959.0388476 | 873.6538977 | 0.285049826 |

| | | | | | |
|---|---|---|---|---|---|
| homeostatic | 9dpa | 68.97377978 | 118.2863455 | 93.63006265 | 0.768718459 |
| homeostatic | 9dpa | 278.2974733 | 163.249595 | 220.7735341 | -0.774620235 |
| homeostatic | 9dpa | 16333.69913 | 28426.36192 | 22380.03052 | 0.799341401 |
| homeostatic | 9dpa | 702.9419897 | 584.6735082 | 643.807749 | -0.26417039 |
| homeostatic | 9dpa | 27395.38644 | 35652.89066 | 31524.13855 | 0.380116028 |
| homeostatic | 9dpa | 1492.906624 | 1063.879516 | 1278.39307 | -0.489710404 |
| homeostatic | 9dpa | 82.33979717 | 44.99478547 | 63.66729132 | -0.869006713 |
| homeostatic | 9dpa | 0 | 103.4916945 | 51.74584726 | 9.083417298 |
| homeostatic | 9dpa | 8.59238005 | 49.61927708 | 29.10582856 | 2.526452086 |
| homeostatic | 9dpa | 51.04134399 | 24.05202702 | 37.5466855 | -1.105961021 |
| homeostatic | 9dpa | 1746.102655 | 2202.687189 | 1974.394922 | 0.335160621 |
| homeostatic | 9dpa | 107.8285534 | 50.04922971 | 78.93889155 | -1.099324902 |
| homeostatic | 9dpa | 1839.133617 | 2718.215159 | 2278.674388 | 0.563867116 |
| homeostatic | 9dpa | 112.4165945 | 162.0127667 | 137.2146806 | 0.532261866 |
| homeostatic | 9dpa | 110.9075182 | 248.8702005 | 179.8888594 | 1.163034044 |
| homeostatic | 9dpa | 48.5838344 | 8.942930368 | 28.76338238 | -2.419498665 |
| homeostatic | 9dpa | 264.2244933 | 336.7493494 | 300.4869213 | 0.353874458 |
| homeostatic | 9dpa | 1010.626519 | 833.9850272 | 922.3057733 | -0.278299282 |
| homeostatic | 9dpa | 49.32347384 | 184.6010642 | 116.962269 | 1.908105352 |
| homeostatic | 9dpa | 308.0893208 | 171.2575322 | 239.6734265 | -0.855182028 |
| homeostatic | 9dpa | 2178.882395 | 2939.144353 | 2559.013374 | 0.432669543 |
| homeostatic | 9dpa | 205.4345613 | 623.5928984 | 414.5137298 | 1.603731865 |
| homeostatic | 9dpa | 24.43563718 | 79.64139422 | 52.0385157 | 1.712763636 |
| homeostatic | 9dpa | 260.6542705 | 386.8711432 | 323.7627069 | 0.573214284 |
| homeostatic | 9dpa | 586.7314725 | 1026.631042 | 806.6812575 | 0.805693278 |
| homeostatic | 9dpa | 93.43882423 | 41.97810494 | 67.70846459 | -1.158143966 |
| homeostatic | 9dpa | 634.4051777 | 907.8422681 | 771.1237229 | 0.519438211 |
| homeostatic | 9dpa | 898.6395553 | 1102.382695 | 1000.511125 | 0.297408103 |
| homeostatic | 9dpa | 4379.756907 | 5786.889261 | 5083.323084 | 0.402075813 |
| homeostatic | 9dpa | 260.730515 | 50.48924699 | 155.609881 | -2.365082755 |
| homeostatic | 9dpa | 314.7962936 | 236.7886879 | 275.7924907 | -0.409349446 |
| homeostatic | 9dpa | 397.9372533 | 100.2531248 | 249.095189 | -1.988448297 |
| homeostatic | 9dpa | 120.2652862 | 62.52324763 | 91.39426692 | -0.959220806 |
| homeostatic | 9dpa | 2206.08567 | 3012.126036 | 2609.105853 | 0.449838258 |
| homeostatic | 9dpa | 1109.511506 | 800.8563 | 955.1839031 | -0.472395738 |
| homeostatic | 9dpa | 90.17427555 | 2.030472137 | 46.10237384 | -5.497937966 |
| homeostatic | 9dpa | 21.73155008 | 63.17669506 | 42.45412257 | 1.532499692 |
| homeostatic | 9dpa | 433.1294925 | 578.7456804 | 505.9375865 | 0.415289646 |
| homeostatic | 9dpa | 150.4519115 | 82.6529627 | 116.5524371 | -0.860584794 |
| homeostatic | 9dpa | 139.8662146 | 409.7549089 | 274.8105617 | 1.551395647 |
| homeostatic | 9dpa | 259.1582034 | 456.346704 | 357.7524537 | 0.817677591 |
| homeostatic | 9dpa | 849.3613112 | 2081.702674 | 1465.531993 | 1.293609232 |
| homeostatic | 9dpa | 302.1028575 | 434.504601 | 368.3037292 | 0.525293244 |
| homeostatic | 9dpa | 457.2215809 | 352.9274866 | 405.0745338 | -0.378650514 |
| homeostatic | 9dpa | 285.3211054 | 75.13134031 | 180.2262228 | -1.924268794 |

| | | | | | |
|---|---|---|---|---|---|
| homeostatic | 9dpa | 127.7129785 | 36.34655605 | 82.02976728 | -1.805142956 |
| homeostatic | 9dpa | 186.8837987 | 282.2591019 | 234.5714503 | 0.59131381 |
| homeostatic | 9dpa | 458.0355133 | 679.1477701 | 568.5916417 | 0.565531819 |
| homeostatic | 9dpa | 58.81368871 | 129.3735349 | 94.09361181 | 1.133271007 |
| homeostatic | 9dpa | 289.0595996 | 410.3846047 | 349.7221022 | 0.504985263 |
| homeostatic | 9dpa | 313.2240886 | 497.5628952 | 405.3934919 | 0.670473287 |
| homeostatic | 9dpa | 0 | 31.37903149 | 15.68951574 | 7.359130224 |
| homeostatic | 9dpa | 79.8243765 | 9.961969878 | 44.89317319 | -2.980835597 |
| homeostatic | 9dpa | 2425.788881 | 3062.509652 | 2744.149267 | 0.336669076 |
| homeostatic | 9dpa | 22.5619346 | 60.4974445 | 41.52968955 | 1.43039635 |
| homeostatic | 9dpa | 177.7128372 | 260.2497447 | 218.9812909 | 0.553096264 |
| homeostatic | 9dpa | 370.2254823 | 477.2174544 | 423.7214684 | 0.371044127 |
| homeostatic | 9dpa | 827.9522077 | 1060.613273 | 944.2827402 | 0.360400689 |
| homeostatic | 9dpa | 26.05870764 | 54.44642167 | 40.25256465 | 1.062264102 |
| homeostatic | 9dpa | 168.9772246 | 457.7629344 | 313.3700795 | 1.435870466 |
| homeostatic | 9dpa | 402.5449281 | 270.0415867 | 336.2932574 | -0.578573621 |
| homeostatic | 9dpa | 111.6084052 | 412.0527501 | 261.8305777 | 1.881994466 |
| homeostatic | 9dpa | 77.78411556 | 126.5116916 | 102.1479036 | 0.705124398 |
| homeostatic | 9dpa | 2429.194276 | 1570.918437 | 2000.056356 | -0.629238329 |
| homeostatic | 9dpa | 462.6228895 | 708.1972664 | 585.410078 | 0.617709266 |
| homeostatic | 9dpa | 1060.750841 | 1360.274832 | 1210.512837 | 0.357724908 |
| homeostatic | 9dpa | 271.7015938 | 556.5388108 | 414.1202023 | 1.034890015 |
| homeostatic | 9dpa | 728.010564 | 1170.072271 | 949.0414174 | 0.685686267 |
| homeostatic | 9dpa | 106.9463809 | 0 | 53.47319047 | -9.271345188 |
| homeostatic | 9dpa | 1333.261037 | 1726.756093 | 1530.008565 | 0.374217785 |
| homeostatic | 9dpa | 26.45154953 | 82.38151793 | 54.41653373 | 1.628656323 |
| homeostatic | 9dpa | 49.12378758 | 13.6408293 | 31.38230844 | -1.845127586 |
| homeostatic | 9dpa | 814.5634256 | 651.5508854 | 733.0571555 | -0.323387646 |
| homeostatic | 9dpa | 3681.372894 | 4966.73395 | 4324.053422 | 0.432474741 |
| homeostatic | 9dpa | 1531.424615 | 2234.055754 | 1882.740184 | 0.544027281 |
| homeostatic | 9dpa | 837.4474918 | 1026.360921 | 931.9042064 | 0.293916502 |
| homeostatic | 9dpa | 93.11473757 | 158.4326168 | 125.7736772 | 0.765398406 |
| homeostatic | 9dpa | 1138.823083 | 1622.36971 | 1380.596397 | 0.51210223 |
| homeostatic | 9dpa | 88.30970661 | 0 | 44.15485331 | -8.995355994 |
| homeostatic | 9dpa | 247.5555293 | 473.0807101 | 360.3181197 | 0.935129013 |
| homeostatic | 9dpa | 258.4907776 | 404.4971637 | 331.4939707 | 0.651287118 |
| homeostatic | 9dpa | 237.8991216 | 123.5712243 | 180.735173 | -0.949377402 |
| homeostatic | 9dpa | 609.8248968 | 813.9590314 | 711.8919641 | 0.415900606 |
| homeostatic | 9dpa | 284.0603548 | 429.9633308 | 357.0118428 | 0.597546224 |
| homeostatic | 9dpa | 241.2445925 | 125.4176489 | 183.3311207 | -0.951156 |
| homeostatic | 9dpa | 253.8265716 | 372.7462604 | 313.286416 | 0.556607877 |
| homeostatic | 9dpa | 205.8460754 | 139.0209204 | 172.4334979 | -0.566942995 |
| homeostatic | 9dpa | 9107.341693 | 14024.23041 | 11565.78605 | 0.622885285 |
| homeostatic | 9dpa | 84.13208 | 0 | 42.06604 | -8.925448225 |
| homeostatic | 9dpa | 394.1710382 | 583.1133274 | 488.6421828 | 0.567233965 |

| | | | | | |
|---|---|---|---|---|---|
| homeostatic | 9dpa | 380.5129952 | 506.9452804 | 443.7291378 | 0.415019334 |
| homeostatic | 9dpa | 140.5775892 | 388.9182508 | 264.74792 | 1.471816642 |
| homeostatic | 9dpa | 2129.38397 | 2575.491008 | 2352.437489 | 0.2759274 |
| homeostatic | 9dpa | 318.9658692 | 465.4305146 | 392.1981919 | 0.540567432 |
| homeostatic | 9dpa | 119.2758772 | 196.9245294 | 158.1002033 | 0.729739978 |
| homeostatic | 9dpa | 0 | 89.2837999 | 44.64189995 | 8.870569214 |
| homeostatic | 9dpa | 83.47447094 | 0 | 41.73723547 | -8.914088344 |
| homeostatic | 9dpa | 72.15678015 | 26.5470122 | 49.35189618 | -1.445473847 |
| homeostatic | 9dpa | 0 | 99.27819072 | 49.63909536 | 9.023019144 |
| homeostatic | 9dpa | 478.9324059 | 607.7630477 | 543.3477268 | 0.347898645 |
| homeostatic | 9dpa | 275.907363 | 403.7731928 | 339.8402779 | 0.555886663 |
| homeostatic | 9dpa | 440.3273473 | 621.3619159 | 530.8446316 | 0.497430538 |
| homeostatic | 9dpa | 1394.195248 | 1881.701707 | 1637.948477 | 0.432545457 |
| homeostatic | 9dpa | 2397.116159 | 1613.628736 | 2005.372448 | -0.571551026 |
| homeostatic | 9dpa | 93.61166434 | 0 | 46.80583217 | -9.079612286 |
| homeostatic | 9dpa | 197.7909691 | 51.18632254 | 124.4886458 | -1.939234128 |
| homeostatic | 9dpa | 506.4605684 | 656.4963325 | 581.4784504 | 0.375953165 |
| homeostatic | 9dpa | 58.57364438 | 16.54767065 | 37.56065752 | -1.838841988 |
| homeostatic | 9dpa | 232.7473246 | 150.0525734 | 191.399949 | -0.638723214 |
| homeostatic | 9dpa | 40.35651508 | 136.3433159 | 88.34991549 | 1.754263913 |
| homeostatic | 9dpa | 471.9900944 | 882.9644912 | 677.4772928 | 0.904722835 |
| homeostatic | 9dpa | 28.57397842 | 54.85980073 | 41.71688958 | 0.954996558 |
| homeostatic | 9dpa | 310.0167676 | 465.9343979 | 387.9755828 | 0.589275794 |
| homeostatic | 9dpa | 643.9115241 | 377.5544042 | 510.7329641 | -0.772434311 |
| homeostatic | 9dpa | 559.1916544 | 461.694541 | 510.4430977 | -0.275867745 |
| homeostatic | 9dpa | 263.3176294 | 171.1142854 | 217.2159574 | -0.626166898 |
| homeostatic | 9dpa | 4797.617516 | 5656.202239 | 5226.909878 | 0.23813264 |
| homeostatic | 9dpa | 3653.633144 | 4432.700499 | 4043.166822 | 0.279093912 |
| homeostatic | 9dpa | 403.6139796 | 259.9518692 | 331.7829244 | -0.633232957 |
| homeostatic | 9dpa | 302.4789341 | 189.8415634 | 246.1602488 | -0.668502201 |
| homeostatic | 9dpa | 52.42053087 | 228.0754434 | 140.2479871 | 2.120637396 |
| homeostatic | 9dpa | 52.42053087 | 228.0754434 | 140.2479871 | 2.120637396 |
| homeostatic | 9dpa | 74.48045988 | 221.0792193 | 147.7798396 | 1.568726398 |
| homeostatic | 9dpa | 246.307293 | 385.2520044 | 315.7796487 | 0.64644128 |
| homeostatic | 9dpa | 272.2977422 | 385.3224979 | 328.8101201 | 0.5039622 |
| homeostatic | 9dpa | 216.0107219 | 1141.346168 | 678.678445 | 2.400921894 |
| homeostatic | 9dpa | 161.3178384 | 104.2128879 | 132.7653632 | -0.622411904 |
| homeostatic | 9dpa | 0 | 107.9337116 | 53.96685578 | 9.143391672 |
| homeostatic | 9dpa | 97.56836822 | 61.92891562 | 79.74864192 | -0.660135265 |
| homeostatic | 9dpa | 362.9211325 | 251.3378461 | 307.1294893 | -0.524440815 |
| homeostatic | 9dpa | 0 | 90.60100929 | 45.30050465 | 8.891215655 |
| homeostatic | 9dpa | 220.0259887 | 142.4634525 | 181.2447206 | -0.628687331 |
| homeostatic | 9dpa | 139.8517473 | 88.41344265 | 114.132595 | -0.659138527 |
| homeostatic | 9dpa | 266.4905659 | 147.2536847 | 206.8721253 | -0.862575909 |
| homeostatic | 9dpa | 5761.408867 | 7630.937235 | 6696.173051 | 0.405689697 |

| | | | | | |
|---|---|---|---|---|---|
| homeostatic | 9dpa | 262.3078782 | 137.9761959 | 200.1420371 | -0.932353626 |
| homeostatic | 9dpa | 1827.514741 | 1481.828112 | 1654.671427 | -0.302236543 |
| homeostatic | 9dpa | 92.89839596 | 229.2375351 | 161.0679655 | 1.303485371 |
| homeostatic | 9dpa | 490.8250143 | 604.5821332 | 547.7035737 | 0.296595588 |
| homeostatic | 9dpa | 54.02759066 | 3.39362633 | 28.7106085 | -3.940355339 |
| homeostatic | 9dpa | 121.8760277 | 196.0656508 | 158.9708392 | 0.684103158 |
| homeostatic | 9dpa | 104.2424162 | 0 | 52.12120809 | -9.234853345 |
| homeostatic | 9dpa | 192.1027546 | 72.0990791 | 132.1009169 | -1.415438188 |
| homeostatic | 9dpa | 208.0950284 | 395.2556354 | 301.6753319 | 0.921904929 |
| homeostatic | 9dpa | 84.01543864 | 0 | 42.00771932 | -8.923209379 |
| homeostatic | 9dpa | 255.476984 | 420.8079224 | 338.1424532 | 0.723961296 |
| homeostatic | 9dpa | 66.8731506 | 31.74384496 | 49.30849778 | -1.094135399 |
| homeostatic | 9dpa | 2876.722495 | 3347.744164 | 3112.233329 | 0.218690834 |
| homeostatic | 9dpa | 194.5229431 | 65.64825234 | 130.0855977 | -1.572082281 |
| homeostatic | 9dpa | 630.5062047 | 989.6996488 | 810.1029267 | 0.648804111 |
| homeostatic | 9dpa | 1921.558331 | 1304.907393 | 1613.232862 | -0.55966517 |
| homeostatic | 9dpa | 143.8009656 | 99.58879355 | 121.6948796 | -0.530284919 |
| homeostatic | 9dpa | 251.9728938 | 162.644846 | 207.3088699 | -0.64037225 |
| homeostatic | 9dpa | 240.407771 | 332.1965165 | 286.3021437 | 0.465534813 |
| homeostatic | 9dpa | 1746.647425 | 2262.375273 | 2004.511349 | 0.373469498 |
| homeostatic | 9dpa | 317.637686 | 223.029604 | 270.333645 | -0.513749698 |
| homeostatic | 9dpa | 613.3826481 | 1332.56819 | 972.9754188 | 1.118985635 |
| homeostatic | 9dpa | 182.3067251 | 104.1190094 | 143.2128672 | -0.817610648 |
| homeostatic | 9dpa | 0 | 97.75003555 | 48.87501778 | 9.000516011 |
| homeostatic | 9dpa | 60.1179536 | 135.619593 | 97.86877328 | 1.169439324 |
| homeostatic | 9dpa | 147.954244 | 255.0085021 | 201.4813731 | 0.786498367 |
| homeostatic | 9dpa | 68.59972811 | 34.10383605 | 51.35178208 | -1.024537268 |
| homeostatic | 9dpa | 199.7327234 | 294.6851806 | 247.208952 | 0.558665022 |
| homeostatic | 9dpa | 197.7333713 | 133.4633312 | 165.5983513 | -0.564492094 |
| homeostatic | 9dpa | 20.84423164 | 78.55204979 | 49.69814071 | 1.907617095 |
| homeostatic | 9dpa | 119.3247243 | 175.772488 | 147.5486061 | 0.556607426 |
| homeostatic | 9dpa | 301.9367944 | 377.3832792 | 339.6600368 | 0.323017968 |
| homeostatic | 9dpa | 420.1101674 | 568.3813419 | 494.2457546 | 0.438645888 |
| homeostatic | 9dpa | 88.22007425 | 0 | 44.11003713 | -8.99385589 |
| homeostatic | 9dpa | 555.989867 | 761.8195104 | 658.9046887 | 0.453262882 |
| homeostatic | 9dpa | 332.8557116 | 137.4965363 | 235.1761239 | -1.272648434 |
| homeostatic | 9dpa | 69179.60194 | 82416.44817 | 75798.02505 | 0.252575461 |
| homeostatic | 9dpa | 85.60035471 | 0 | 42.80017736 | -8.950142975 |
| homeostatic | 9dpa | 2537.737135 | 1301.208997 | 1919.473066 | -0.963299888 |
| homeostatic | 9dpa | 2563.858671 | 2037.432859 | 2300.645765 | -0.331611382 |
| homeostatic | 9dpa | 298.9319283 | 162.5135034 | 230.7227159 | -0.885526128 |
| homeostatic | 9dpa | 716.3105925 | 1117.571561 | 916.9410769 | 0.641885214 |
| homeostatic | 9dpa | 117.7981794 | 334.8256851 | 226.3119322 | 1.506996276 |
| homeostatic | 9dpa | 607.1454139 | 470.554158 | 538.8497859 | -0.364180588 |
| homeostatic | 9dpa | 4177.772393 | 5216.421975 | 4697.097184 | 0.319945332 |

| | | | | | |
|---|---|---|---|---|---|
| homeostatic | 9dpa | 37.55206748 | 73.94301876 | 55.74754312 | 0.98253491 |
| homeostatic | 9dpa | 10.88988373 | 75.81314044 | 43.35151208 | 2.803191764 |
| homeostatic | 9dpa | 659.3466601 | 481.8404898 | 570.5935749 | -0.456506361 |
| homeostatic | 9dpa | 282.1442569 | 186.6898733 | 234.4170651 | -0.604044128 |
| homeostatic | 9dpa | 23.07014657 | 68.84791965 | 45.95903311 | 1.578188621 |
| homeostatic | 9dpa | 130.5517711 | 187.9804091 | 159.2660901 | 0.518145592 |
| homeostatic | 9dpa | 1481.411903 | 1734.426427 | 1607.919165 | 0.22725976 |
| homeostatic | 9dpa | 1051.288745 | 744.2680234 | 897.7783839 | -0.500103021 |
| homeostatic | 9dpa | 2127.555148 | 2650.887832 | 2389.22149 | 0.318460967 |
| homeostatic | 9dpa | 506.7621545 | 1004.991043 | 755.876599 | 0.988741081 |
| homeostatic | 9dpa | 76.95126082 | 19.91666048 | 48.43396065 | -1.94133779 |
| homeostatic | 9dpa | 254.4552442 | 167.6078596 | 211.0315519 | -0.603333726 |
| homeostatic | 9dpa | 31.37789375 | 82.72365043 | 57.05077209 | 1.391168381 |
| homeostatic | 9dpa | 3924.032573 | 5281.9192 | 4602.975887 | 0.429228326 |
| homeostatic | 9dpa | 52.49064581 | 115.5743186 | 84.03248218 | 1.144904487 |
| homeostatic | 9dpa | 251.3106611 | 153.3958451 | 202.3532531 | -0.718728948 |
| homeostatic | 9dpa | 194.0231307 | 138.0322525 | 166.0276916 | -0.501155302 |
| homeostatic | 9dpa | 55.39095675 | 192.1925593 | 123.791758 | 1.797951063 |
| homeostatic | 9dpa | 6.019566256 | 26.32321186 | 16.17138906 | 2.136309561 |
| homeostatic | 9dpa | 4115.05162 | 3173.993105 | 3644.522363 | -0.37529951 |
| homeostatic | 9dpa | 49.95842435 | 84.00489344 | 66.98165889 | 0.752677381 |
| homeostatic | 9dpa | 97.40578482 | 241.8784407 | 169.6421128 | 1.314412584 |
| homeostatic | 9dpa | 1569.744874 | 1896.743239 | 1733.244057 | 0.27427587 |
| homeostatic | 9dpa | 88.64921433 | 129.9565038 | 109.3028591 | 0.55076386 |
| homeostatic | 9dpa | 384.8118427 | 280.4283755 | 332.6201091 | -0.452225855 |
| homeostatic | 9dpa | 0 | 89.97121842 | 44.98560921 | 8.880896906 |
| homeostatic | 9dpa | 156.8043074 | 83.21212958 | 120.0082185 | -0.922873015 |
| homeostatic | 9dpa | 125.6242144 | 46.62518308 | 86.12469875 | -1.434881045 |
| homeostatic | 9dpa | 125.6242144 | 46.62518308 | 86.12469875 | -1.434881045 |
| homeostatic | 9dpa | 0 | 83.18461191 | 41.59230595 | 8.768121987 |
| homeostatic | 9dpa | 76.86622376 | 0 | 38.43311188 | -8.795165044 |
| homeostatic | 9dpa | 1887.110403 | 2330.139531 | 2108.624967 | 0.304810533 |
| homeostatic | 9dpa | 0 | 97.16373282 | 48.58186641 | 8.992048077 |
| homeostatic | 9dpa | 1118.437001 | 1512.516272 | 1315.476636 | 0.434685557 |
| homeostatic | 9dpa | 120.0131387 | 80.25702976 | 100.1350842 | -0.579045256 |
| homeostatic | 9dpa | 23.46123494 | 72.55346301 | 48.00734897 | 1.6265877 |
| homeostatic | 9dpa | 199.7412165 | 296.121513 | 247.9313647 | 0.563186339 |
| homeostatic | 9dpa | 131.7323643 | 87.07141164 | 109.401888 | -0.600633143 |
| homeostatic | 9dpa | 956.0037376 | 1131.435473 | 1043.719605 | 0.244370306 |
| homeostatic | 9dpa | 267.7143582 | 188.0874861 | 227.9009222 | -0.517099368 |
| homeostatic | 9dpa | 8.620087672 | 36.81870016 | 22.71939392 | 2.071971683 |
| homeostatic | 9dpa | 48.94423231 | 124.115382 | 86.52980717 | 1.340353346 |
| homeostatic | 9dpa | 721.0124818 | 1037.910415 | 879.4614484 | 0.527874937 |
| homeostatic | 9dpa | 297.2477032 | 107.0935143 | 202.1706087 | -1.467719989 |
| homeostatic | 9dpa | 655.0105511 | 834.6818999 | 744.8462255 | 0.35141006 |

| | | | | | |
|---|---|---|---|---|---|
| homeostatic | 9dpa | 36.6046734 | 73.46500384 | 55.03483862 | 1.014990131 |
| homeostatic | 9dpa | 2189.849238 | 1562.931917 | 1876.390578 | -0.487723462 |
| homeostatic | 9dpa | 298.5050496 | 371.6427483 | 335.073899 | 0.322495569 |
| homeostatic | 9dpa | 435.6686951 | 330.8125493 | 383.2406222 | -0.399773571 |
| homeostatic | 9dpa | 752.4815923 | 534.8084994 | 643.6450459 | -0.494101447 |
| homeostatic | 9dpa | 874.3410001 | 1325.663672 | 1100.002336 | 0.600237781 |
| homeostatic | 9dpa | 268.0216727 | 137.1189709 | 202.5703218 | -0.972870849 |
| homeostatic | 9dpa | 34.79379445 | 75.62663709 | 55.21021577 | 1.106707265 |
| homeostatic | 9dpa | 629.2431009 | 336.7830291 | 483.013065 | -0.900350315 |
| homeostatic | 9dpa | 0 | 94.15997238 | 47.07998619 | 8.946482069 |
| homeostatic | 9dpa | 59.37791873 | 125.7734836 | 92.57570115 | 1.081507044 |
| homeostatic | 9dpa | 102.9539933 | 154.6497241 | 128.8018587 | 0.592156444 |
| homeostatic | 9dpa | 693.9798266 | 448.5348487 | 571.2573377 | -0.630257411 |
| homeostatic | 9dpa | 484.9808753 | 355.0820334 | 420.0314544 | -0.451287605 |
| homeostatic | 9dpa | 147.0770235 | 353.5354558 | 250.3062397 | 1.264460807 |
| homeostatic | 9dpa | 75.54493418 | 0 | 37.77246709 | -8.770059142 |
| homeostatic | 9dpa | 423.0335083 | 513.0180412 | 468.0257747 | 0.279826548 |
| homeostatic | 9dpa | 76535.63684 | 91387.32385 | 83961.48035 | 0.255918462 |
| homeostatic | 9dpa | 0 | 84.669903 | 42.3349515 | 8.794187953 |
| homeostatic | 9dpa | 241.5306958 | 322.7242022 | 282.127449 | 0.413526821 |
| homeostatic | 9dpa | 76.72506612 | 0 | 38.36253306 | -8.792569765 |
| homeostatic | 9dpa | 219.4704014 | 310.6552952 | 265.0628483 | 0.504685821 |
| homeostatic | 9dpa | 46.17722372 | 85.76516081 | 65.97119226 | 0.900534652 |
| homeostatic | 9dpa | 0 | 85.82772633 | 42.91386316 | 8.813151221 |
| homeostatic | 9dpa | 172.9304778 | 231.8569391 | 202.3937084 | 0.420127001 |
| homeostatic | 9dpa | 21.00562923 | 47.47229334 | 34.23896128 | 1.174483598 |
| homeostatic | 9dpa | 63.30526196 | 127.6553618 | 95.4803119 | 1.009349921 |
| homeostatic | 9dpa | 116.8114572 | 38.00053985 | 77.40599854 | -1.625276495 |
| homeostatic | 9dpa | 197.4179196 | 304.3111422 | 250.8645309 | 0.621531936 |
| homeostatic | 9dpa | 516.8682981 | 1005.156333 | 761.0123154 | 0.958941749 |
| homeostatic | 9dpa | 575.0289236 | 922.3901463 | 748.7095349 | 0.682924376 |
| homeostatic | 9dpa | 77.42191409 | 0 | 38.71095704 | -8.805751523 |
| homeostatic | 9dpa | 0 | 88.40046599 | 44.200233 | 8.855732756 |
| homeostatic | 9dpa | 110.2364956 | 31.81006467 | 71.02328016 | -1.782492078 |
| homeostatic | 9dpa | 4339.490712 | 3929.298213 | 4134.394462 | -0.14293001 |
| homeostatic | 9dpa | 151.7035835 | 77.89740377 | 114.8004936 | -0.967139131 |
| homeostatic | 9dpa | 1010.263099 | 548.9677482 | 779.6154238 | -0.881068518 |
| homeostatic | 9dpa | 324.2196093 | 165.516555 | 244.8680822 | -0.969452361 |
| homeostatic | 9dpa | 82.56744707 | 44.47814516 | 63.52279611 | -0.893030285 |
| homeostatic | 9dpa | 207.847712 | 59.51652272 | 133.6821174 | -1.801414957 |
| homeostatic | 9dpa | 80.06422914 | 22.45971331 | 51.26197123 | -1.821823626 |
| homeostatic | 9dpa | 38.01722802 | 374.5014318 | 206.2593299 | 3.300508639 |
| homeostatic | 9dpa | 373.6889517 | 291.2126752 | 332.4508135 | -0.36888397 |
| homeostatic | 9dpa | 937.7773645 | 583.0741146 | 760.4257395 | -0.686758328 |
| homeostatic | 9dpa | 615.4683519 | 889.205417 | 752.3368845 | 0.533770211 |

| | | | | | |
|---|---|---|---|---|---|
| homeostatic | 9dpa | 216.0815925 | 137.5896838 | 176.8356381 | -0.656721563 |
| homeostatic | 9dpa | 3821.533035 | 3179.407311 | 3500.470173 | -0.265008224 |
| homeostatic | 9dpa | 0 | 110.2190846 | 55.10954231 | 9.173540993 |
| homeostatic | 9dpa | 1381.076492 | 1694.208818 | 1537.642655 | 0.29631505 |
| homeostatic | 9dpa | 432.8021531 | 142.3951251 | 287.5986391 | -1.597992806 |
| homeostatic | 9dpa | 1375.531067 | 912.9860089 | 1144.258538 | -0.592444108 |
| homeostatic | 9dpa | 597.554441 | 394.9223988 | 496.2384199 | -0.596380343 |
| homeostatic | 9dpa | 838.6705101 | 715.7200127 | 777.1952614 | -0.229380902 |
| homeostatic | 9dpa | 3.261293221 | 29.03400194 | 16.14764758 | 3.131832048 |
| homeostatic | 9dpa | 81.87518637 | 0 | 40.93759318 | -8.886371141 |
| homeostatic | 9dpa | 170.4251224 | 537.9639198 | 354.1945211 | 1.658066265 |
| homeostatic | 9dpa | 10.89478904 | 32.0056599 | 21.45022447 | 1.561794124 |
| homeostatic | 9dpa | 73.27198599 | 0 | 36.635993 | -8.725901549 |
| homeostatic | 9dpa | 102.9261625 | 47.7874532 | 75.35680784 | -1.122458432 |
| homeostatic | 9dpa | 763.1177867 | 453.2395121 | 608.1786494 | -0.752384608 |
| homeostatic | 9dpa | 1090.272138 | 844.4948283 | 967.3834829 | -0.368183484 |
| homeostatic | 9dpa | 90.85551943 | 131.8948877 | 111.3752036 | 0.540354141 |
| homeostatic | 9dpa | 384.0299974 | 568.5575806 | 476.293789 | 0.566901943 |
| homeostatic | 9dpa | 791.077182 | 581.3488171 | 686.2129996 | -0.444436207 |
| homeostatic | 9dpa | 959.0447102 | 787.7133257 | 873.379018 | -0.28255597 |
| homeostatic | 9dpa | 367.6879056 | 169.9710057 | 268.8294557 | -1.108684959 |
| homeostatic | 9dpa | 58.89482263 | 122.4695278 | 90.6821752 | 1.047776457 |
| homeostatic | 9dpa | 270.5591793 | 651.816361 | 461.1877701 | 1.270296605 |
| homeostatic | 9dpa | 30.93897274 | 158.4932749 | 94.71612381 | 2.362219107 |
| homeostatic | 9dpa | 595.4178345 | 1028.890037 | 812.1539357 | 0.787998135 |
| homeostatic | 9dpa | 0 | 85.26010722 | 42.63005361 | 8.803243642 |
| homeostatic | 9dpa | 260.9441019 | 344.4251869 | 302.6846444 | 0.395030669 |
| homeostatic | 9dpa | 89.85575986 | 241.3689948 | 165.6123773 | 1.427293008 |
| homeostatic | 9dpa | 68.94447053 | 0 | 34.47223527 | -8.638233348 |
| homeostatic | 9dpa | 428.653654 | 288.4218981 | 358.537776 | -0.572881948 |
| homeostatic | 9dpa | 68.60809424 | 275.460327 | 172.0342106 | 2.001928188 |
| homeostatic | 9dpa | 973.641291 | 1340.171125 | 1156.906208 | 0.46111967 |
| homeostatic | 9dpa | 460.4982709 | 590.9266797 | 525.7124753 | 0.360156098 |
| homeostatic | 9dpa | 72.62915709 | 0 | 36.31457855 | -8.713217069 |
| homeostatic | 9dpa | 73.16692983 | 0 | 36.58346491 | -8.723850787 |
| homeostatic | 9dpa | 459.6893414 | 276.8419815 | 368.2656615 | -0.733530423 |
| homeostatic | 9dpa | 11797.69627 | 9432.773879 | 10615.23507 | -0.32288212 |
| homeostatic | 9dpa | 155.3721196 | 59.90473523 | 107.6384274 | -1.37178929 |
| homeostatic | 9dpa | 17576.25413 | 7679.372579 | 12627.81336 | -1.194526384 |
| homeostatic | 9dpa | 505.3644348 | 361.1829406 | 433.2736877 | -0.489509493 |
| homeostatic | 9dpa | 470.1691899 | 335.6595117 | 402.9143508 | -0.487888645 |
| homeostatic | 9dpa | 48.69272081 | 79.70509051 | 64.19890566 | 0.71073349 |
| homeostatic | 9dpa | 129.4393641 | 89.45882418 | 109.4490941 | -0.533516416 |
| homeostatic | 9dpa | 4248.413881 | 6228.000812 | 5238.207347 | 0.552174838 |
| homeostatic | 9dpa | 453.2524867 | 336.1456535 | 394.6990701 | -0.435792633 |

| | | | | | |
|---|---|---|---|---|---|
| homeostatic | 9dpa | 78.98650859 | 0 | 39.49325429 | -8.834595604 |
| homeostatic | 9dpa | 184.253608 | 64.74353585 | 124.4985719 | -1.509688552 |
| homeostatic | 9dpa | 427.6516654 | 156.6357276 | 292.1436965 | -1.449818268 |
| homeostatic | 9dpa | 178.4018395 | 69.24646775 | 123.8241536 | -1.363666943 |
| homeostatic | 9dpa | 49.49698331 | 166.7040711 | 108.1005272 | 1.754475925 |
| homeostatic | 9dpa | 238.5093025 | 379.1680159 | 308.8386592 | 0.673567054 |
| homeostatic | 9dpa | 5.37539955 | 97.34852124 | 51.36196039 | 4.165925142 |
| homeostatic | 9dpa | 130.6937432 | 77.53295397 | 104.1133486 | -0.763672629 |
| homeostatic | 9dpa | 42.0976892 | 10.16227994 | 26.12998457 | -2.0949919 |
| homeostatic | 9dpa | 4616.988302 | 5746.096027 | 5181.542164 | 0.316318578 |
| homeostatic | 9dpa | 3548.74162 | 4368.049276 | 3958.395448 | 0.299941973 |
| homeostatic | 9dpa | 8245.421994 | 11441.55438 | 9843.488188 | 0.472858928 |
| homeostatic | 9dpa | 241.8580439 | 176.8605899 | 209.3593169 | -0.462491163 |
| homeostatic | 9dpa | 0 | 83.45917868 | 41.72958934 | 8.772552725 |
| homeostatic | 9dpa | 152.4866081 | 237.8048483 | 195.1457282 | 0.644173486 |
| homeostatic | 9dpa | 179.5736101 | 524.3388764 | 351.9562432 | 1.547755146 |
| homeostatic | 9dpa | 326.9073095 | 408.8520058 | 367.8796576 | 0.328336405 |
| homeostatic | 9dpa | 76.44066899 | 0 | 38.22033449 | -8.787048346 |
| homeostatic | 9dpa | 254.1367389 | 178.7941526 | 216.4654457 | -0.502169005 |
| homeostatic | 9dpa | 0 | 85.67859497 | 42.83929749 | 8.81029966 |
| homeostatic | 9dpa | 27.84699393 | 61.79567712 | 44.82133552 | 1.14739395 |
| homeostatic | 9dpa | 43.99928174 | 138.6691943 | 91.33423803 | 1.652397828 |
| homeostatic | 9dpa | 1444.013863 | 1925.034032 | 1684.523948 | 0.4153581 |
| homeostatic | 9dpa | 0 | 76.2007256 | 38.1003628 | 8.641363772 |
| homeostatic | 9dpa | 38.73720616 | 132.7337574 | 85.73548176 | 1.773289196 |
| homeostatic | 9dpa | 68.22115214 | 0 | 34.11057607 | -8.623127396 |
| homeostatic | 9dpa | 5648.780553 | 6660.173747 | 6154.47715 | 0.237940399 |
| homeostatic | 9dpa | 269.7906259 | 346.1256137 | 307.9581198 | 0.361945579 |
| homeostatic | 9dpa | 861.2558001 | 1029.710021 | 945.4829106 | 0.258478888 |
| homeostatic | 9dpa | 341.3573751 | 261.5027107 | 301.4300429 | -0.390499832 |
| homeostatic | 9dpa | 180.7632027 | 62.44411265 | 121.6036577 | -1.532980096 |
| homeostatic | 9dpa | 127.0297883 | 201.491033 | 164.2604107 | 0.664129319 |
| homeostatic | 9dpa | 573.7479252 | 356.8419891 | 465.2949572 | -0.686207796 |
| homeostatic | 9dpa | 451.1545682 | 284.1578825 | 367.6562253 | -0.667647868 |
| homeostatic | 9dpa | 800.8442714 | 1111.305533 | 956.0749022 | 0.471918138 |
| homeostatic | 9dpa | 369.9996878 | 260.1885947 | 315.0941413 | -0.510153414 |
| homeostatic | 9dpa | 178.4513941 | 304.2054433 | 241.3284187 | 0.772882198 |
| homeostatic | 9dpa | 238.5275166 | 323.0194321 | 280.7734743 | 0.434950869 |
| homeostatic | 9dpa | 564.5646643 | 368.3843789 | 466.4745216 | -0.619731657 |
| homeostatic | 9dpa | 60.27257485 | 29.97297612 | 45.12277548 | -1.016463479 |
| homeostatic | 9dpa | 66.62660216 | 188.0461195 | 127.3363608 | 1.497368237 |
| homeostatic | 9dpa | 89.69908855 | 45.78190328 | 67.74049592 | -0.971106323 |
| homeostatic | 9dpa | 326.4390081 | 244.5561709 | 285.4975895 | -0.423998665 |
| homeostatic | 9dpa | 1703.750854 | 1051.322308 | 1377.536581 | -0.697176523 |
| homeostatic | 9dpa | 1773.688876 | 2626.382582 | 2200.035729 | 0.566102353 |

| | | | | | |
|---|---|---|---|---|---|
| homeostatic | 9dpa | 18453.57846 | 23516.66527 | 20985.12186 | 0.349847323 |
| homeostatic | 9dpa | 12.33503598 | 38.90129815 | 25.61816707 | 1.653471721 |
| homeostatic | 9dpa | 0 | 70.10514843 | 35.05257421 | 8.522038609 |
| homeostatic | 9dpa | 54.47525377 | 95.60413464 | 75.03969421 | 0.823423963 |
| homeostatic | 9dpa | 271.0234665 | 171.6921177 | 221.3577921 | -0.655304765 |
| homeostatic | 9dpa | 116.6984363 | 71.14138507 | 93.9199107 | -0.70998253 |
| homeostatic | 9dpa | 80.06051746 | 147.5212204 | 113.7908689 | 0.87519502 |
| homeostatic | 9dpa | 86.84065837 | 128.8312987 | 107.8359786 | 0.56953273 |
| homeostatic | 9dpa | 53.93343021 | 25.94437155 | 39.93890088 | -1.073107475 |
| homeostatic | 9dpa | 163.4471434 | 260.3224901 | 211.8848168 | 0.668762813 |
| homeostatic | 9dpa | 1352.86838 | 1625.771723 | 1489.320052 | 0.265711811 |
| homeostatic | 9dpa | 4369.464041 | 1807.407387 | 3088.435714 | -1.273782004 |
| homeostatic | 9dpa | 262.1280855 | 139.3216792 | 200.7248824 | -0.913845391 |
| homeostatic | 9dpa | 71.56572388 | 0 | 35.78286194 | -8.692321091 |
| homeostatic | 9dpa | 391.265921 | 920.9429455 | 656.1044333 | 1.235798973 |
| homeostatic | 9dpa | 268.8227545 | 473.3733767 | 371.0980656 | 0.817575685 |
| homeostatic | 9dpa | 78.28548473 | 368.5054848 | 223.3954848 | 2.235354173 |
| homeostatic | 9dpa | 476.4903393 | 389.5398357 | 433.0150875 | -0.286579863 |
| homeostatic | 9dpa | 2849.551791 | 1971.639282 | 2410.595537 | -0.531167098 |
| homeostatic | 9dpa | 0 | 83.73490356 | 41.86745178 | 8.77742695 |
| homeostatic | 9dpa | 6198.035206 | 1860.888222 | 4029.461714 | -1.735632936 |
| homeostatic | 9dpa | 155.3251306 | 281.1945154 | 218.259823 | 0.856817904 |
| homeostatic | 9dpa | 605.5718484 | 403.0745903 | 504.3232193 | -0.589514412 |
| homeostatic | 9dpa | 73.67154562 | 0 | 36.83577281 | -8.733640105 |
| homeostatic | 9dpa | 66.37806212 | 0 | 33.18903106 | -8.583547795 |
| homeostatic | 9dpa | 820.2463388 | 521.0573514 | 670.6518451 | -0.654635181 |
| homeostatic | 9dpa | 189.720885 | 93.15309906 | 141.436992 | -1.019479471 |
| homeostatic | 9dpa | 1287.968842 | 984.1191229 | 1136.043982 | -0.389205751 |
| homeostatic | 9dpa | 120.6714777 | 68.1573802 | 94.41442893 | -0.835471039 |
| homeostatic | 9dpa | 1594.111383 | 1961.625847 | 1777.868615 | 0.300603048 |
| homeostatic | 9dpa | 473.6331652 | 740.0027694 | 606.8179673 | 0.644959359 |
| homeostatic | 9dpa | 38.38431296 | 140.7646605 | 89.57448672 | 1.872383563 |
| homeostatic | 9dpa | 3732.652395 | 7404.023351 | 5568.337873 | 0.988214605 |
| homeostatic | 9dpa | 1473.894185 | 1175.032075 | 1324.46313 | -0.325303185 |
| homeostatic | 9dpa | 814.635306 | 1254.288659 | 1034.461983 | 0.622379555 |
| homeostatic | 9dpa | 800.8647245 | 960.0894891 | 880.4771068 | 0.265821992 |
| homeostatic | 9dpa | 187.7185444 | 265.9182816 | 226.818413 | 0.502343289 |
| homeostatic | 9dpa | 247.2897527 | 390.2551613 | 318.772457 | 0.654535184 |
| homeostatic | 9dpa | 850.3043953 | 1051.285474 | 950.7949344 | 0.309454256 |
| homeostatic | 9dpa | 970.1380506 | 608.6002601 | 789.3691554 | -0.674115949 |
| homeostatic | 9dpa | 222.5549953 | 67.23590257 | 144.8954489 | -1.728101303 |
| homeostatic | 9dpa | 3250.757947 | 4185.570141 | 3718.164044 | 0.365303617 |
| homeostatic | 9dpa | 0 | 68.68302026 | 34.34151013 | 8.49238329 |
| homeostatic | 9dpa | 276.0405874 | 139.6015737 | 207.8210806 | -0.98746646 |
| homeostatic | 9dpa | 482.0160717 | 647.0138761 | 564.5149739 | 0.426997674 |

| | | | | | |
|---|---|---|---|---|---|
| homeostatic | 9dpa | 1322.955514 | 3034.20729 | 2178.581402 | 1.197210228 |
| homeostatic | 9dpa | 1110.098718 | 1694.362756 | 1402.230737 | 0.610572062 |
| homeostatic | 9dpa | 3159.483664 | 1501.72967 | 2330.606667 | -1.07353216 |
| homeostatic | 9dpa | 103.2593623 | 189.6169645 | 146.4381634 | 0.8712534 |
| homeostatic | 9dpa | 72.22419873 | 185.1637375 | 128.6939681 | 1.359086551 |
| homeostatic | 9dpa | 51.98417551 | 88.77053639 | 70.37735595 | 0.774962952 |
| homeostatic | 9dpa | 45.59047399 | 119.5833392 | 82.58690661 | 1.384468648 |
| homeostatic | 9dpa | 268.2115259 | 156.4651413 | 212.3383336 | -0.784856256 |
| homeostatic | 9dpa | 573.7694071 | 370.9690499 | 472.3692285 | -0.629521194 |
| homeostatic | 9dpa | 0 | 75.44165319 | 37.72082659 | 8.627482471 |
| homeostatic | 9dpa | 3393.963005 | 4168.867448 | 3781.415226 | 0.296741986 |
| homeostatic | 9dpa | 209.8062091 | 159.6274944 | 184.7168517 | -0.390830093 |
| homeostatic | 9dpa | 383.3979394 | 481.2999032 | 432.3489213 | 0.329598268 |
| homeostatic | 9dpa | 5577.477246 | 7294.048575 | 6435.762911 | 0.386956896 |
| homeostatic | 9dpa | 1131.046022 | 1577.737062 | 1354.391542 | 0.481899722 |
| homeostatic | 9dpa | 91.79553226 | 2.12617304 | 46.96085265 | -5.429090454 |
| homeostatic | 9dpa | 53.152731 | 128.2424977 | 90.69761432 | 1.265497822 |
| homeostatic | 9dpa | 650.600867 | 459.7130881 | 555.1569775 | -0.500719164 |
| homeostatic | 9dpa | 409.4133163 | 511.9005386 | 460.6569275 | 0.319099332 |
| homeostatic | 9dpa | 481.4171728 | 368.2286317 | 424.8229022 | -0.389900929 |
| homeostatic | 9dpa | 991.1519463 | 1907.679149 | 1449.415547 | 0.94546651 |
| homeostatic | 9dpa | 66.25047312 | 0 | 33.12523656 | -8.580495892 |
| homeostatic | 9dpa | 177.0012396 | 235.5881526 | 206.2946961 | 0.410096977 |
| homeostatic | 9dpa | 1.856257731 | 23.07435162 | 12.46530467 | 3.654022723 |
| homeostatic | 9dpa | 157.7888788 | 244.0769283 | 200.9329035 | 0.630999845 |
| homeostatic | 9dpa | 9.229024325 | 45.8414418 | 27.53523306 | 2.309018882 |
| homeostatic | 9dpa | 338.3245572 | 419.0062235 | 378.6653903 | 0.316068703 |
| homeostatic | 9dpa | 78.33021008 | 0 | 39.16510504 | -8.822127109 |
| homeostatic | 9dpa | 137.6231293 | 70.1847167 | 103.903923 | -0.981687193 |
| homeostatic | 9dpa | 72.86873614 | 0 | 36.43436807 | -8.718210671 |
| homeostatic | 9dpa | 0 | 64.88867284 | 32.44433642 | 8.410412616 |
| homeostatic | 9dpa | 3.327319229 | 80.89209386 | 42.10970654 | 4.597970771 |
| homeostatic | 9dpa | 309.9832441 | 200.6613681 | 255.3223061 | -0.632392692 |
| homeostatic | 9dpa | 2204.327895 | 1569.249661 | 1886.788778 | -0.489609899 |
| homeostatic | 9dpa | 172.0377833 | 229.0966971 | 200.5672402 | 0.406124601 |
| homeostatic | 9dpa | 0 | 69.52413078 | 34.76206539 | 8.509434942 |
| homeostatic | 9dpa | 20.45762465 | 113.1262193 | 66.79192198 | 2.46840638 |
| homeostatic | 9dpa | 599.3019031 | 219.7487734 | 409.5253382 | -1.450634068 |
| homeostatic | 9dpa | 27.8399589 | 89.81961204 | 58.82978547 | 1.691451667 |
| homeostatic | 9dpa | 433.5222739 | 541.6136023 | 487.5679381 | 0.3233894 |
| homeostatic | 9dpa | 54.09440056 | 275.264239 | 164.6793198 | 2.34850381 |
| homeostatic | 9dpa | 29.58429399 | 117.2534314 | 73.41886269 | 1.98305877 |
| homeostatic | 9dpa | 0 | 86.38096546 | 43.19048273 | 8.822714713 |
| homeostatic | 9dpa | 638.8045386 | 161.9928483 | 400.3986935 | -1.980415346 |
| homeostatic | 9dpa | 118.6318412 | 65.2283863 | 91.93011374 | -0.877447311 |

| | | | | | |
|---|---|---|---|---|---|
| homeostatic | 9dpa | 302.0843095 | 174.0678017 | 238.0760556 | -0.801213405 |
| homeostatic | 9dpa | 28.70956897 | 64.42558355 | 46.56757626 | 1.172712329 |
| homeostatic | 9dpa | 6351.052614 | 8354.59367 | 7352.823142 | 0.395742328 |
| homeostatic | 9dpa | 149.3532007 | 92.62003952 | 120.9866201 | -0.684875519 |
| homeostatic | 9dpa | 385.2303574 | 499.953701 | 442.5920292 | 0.376426438 |
| homeostatic | 9dpa | 428.4200058 | 251.3904898 | 339.9052478 | -0.770786995 |
| homeostatic | 9dpa | 1862.09839 | 2378.496086 | 2120.297238 | 0.354594243 |
| homeostatic | 9dpa | 1469.996294 | 1890.042495 | 1680.019394 | 0.364043343 |
| homeostatic | 9dpa | 562.269807 | 731.8969253 | 647.0833662 | 0.382765661 |
| homeostatic | 9dpa | 265777.6094 | 163461.0113 | 214619.3104 | -0.701265789 |
| homeostatic | 9dpa | 288.3601391 | 474.4020315 | 381.3810853 | 0.718696884 |
| homeostatic | 9dpa | 134.4241215 | 60.75527707 | 97.5896993 | -1.15657915 |
| homeostatic | 9dpa | 3406.062188 | 4268.633669 | 3837.347929 | 0.326500737 |
| homeostatic | 9dpa | 51.099458 | 25.50757221 | 38.30351511 | -0.996418525 |
| homeostatic | 9dpa | 72.36664085 | 0 | 36.18332043 | -8.707815736 |
| homeostatic | 9dpa | 2891.042231 | 2427.406897 | 2659.224564 | -0.252130243 |
| homeostatic | 9dpa | 85.03411374 | 39.64759152 | 62.34085263 | -1.115284233 |
| homeostatic | 9dpa | 303.480007 | 411.4779803 | 357.4789937 | 0.435516126 |
| homeostatic | 9dpa | 17.9908954 | 67.90716539 | 42.94903039 | 1.919379543 |
| homeostatic | 9dpa | 5.41373654 | 57.19667852 | 31.30520753 | 3.397513219 |
| homeostatic | 9dpa | 10.5605696 | 122.8949587 | 66.72776417 | 3.531349082 |
| homeostatic | 9dpa | 427.4485763 | 112.2114525 | 269.8300144 | -1.932006406 |
| homeostatic | 9dpa | 80.82746925 | 138.5897826 | 109.7086259 | 0.7783839 |
| homeostatic | 9dpa | 547.4422765 | 421.7337915 | 484.588034 | -0.376004279 |
| homeostatic | 9dpa | 88.13625506 | 47.08676178 | 67.61150842 | -0.909846933 |
| homeostatic | 9dpa | 66.02376864 | 152.2323071 | 109.1280379 | 1.208802716 |
| homeostatic | 9dpa | 134.2885325 | 68.58518285 | 101.4368577 | -0.968818871 |
| homeostatic | 9dpa | 611.2356899 | 876.566362 | 743.9010259 | 0.521675491 |
| homeostatic | 9dpa | 386.6615693 | 176.3860129 | 281.5237911 | -1.132246271 |
| homeostatic | 9dpa | 13.1231158 | 129.9873811 | 71.55524844 | 3.315120123 |
| homeostatic | 9dpa | 89.51397642 | 25.99937615 | 57.75667629 | -1.796231777 |
| homeostatic | 9dpa | 327.9071071 | 542.6728152 | 435.2899612 | 0.726596828 |
| homeostatic | 9dpa | 904.063211 | 1607.009409 | 1255.53631 | 0.829391737 |
| homeostatic | 9dpa | 163.4799269 | 100.2470038 | 131.8634653 | -0.702895125 |
| homeostatic | 9dpa | 424.1919967 | 286.1534942 | 355.1727454 | -0.574079623 |
| homeostatic | 9dpa | 2900.548387 | 1833.618884 | 2367.083636 | -0.662247597 |
| homeostatic | 9dpa | 0 | 63.52770682 | 31.76385341 | 8.379694746 |
| homeostatic | 9dpa | 535.0730472 | 443.3994616 | 489.2362544 | -0.27550922 |
| homeostatic | 9dpa | 1011.229114 | 1584.281257 | 1297.755185 | 0.648465395 |
| homeostatic | 9dpa | 31.3876319 | 108.5966744 | 69.99215315 | 1.782642632 |
| homeostatic | 9dpa | 218.8599142 | 129.9681571 | 174.4140356 | -0.760460557 |
| homeostatic | 9dpa | 840.2026275 | 1560.773663 | 1200.488145 | 0.892577201 |
| homeostatic | 9dpa | 749.8723428 | 1600.231636 | 1175.05199 | 1.093358222 |
| homeostatic | 9dpa | 4059.558895 | 4918.737593 | 4489.148244 | 0.277046115 |
| homeostatic | 9dpa | 71.10383572 | 131.4622041 | 101.2830199 | 0.889048096 |

| | | | | | |
|---|---|---|---|---|---|
| homeostatic | 9dpa | 552.5446811 | 653.5494929 | 603.047087 | 0.247336261 |
| homeostatic | 9dpa | 32.81239803 | 587.3933652 | 310.1028816 | 4.160577495 |
| homeostatic | 9dpa | 0 | 504.5023917 | 252.2511958 | 11.36855465 |
| homeostatic | 9dpa | 86.14673654 | 41.45101041 | 63.79887347 | -1.055623456 |
| homeostatic | 9dpa | 766.7449934 | 975.0607161 | 870.9028547 | 0.349726337 |
| homeostatic | 9dpa | 284.2959211 | 447.9931881 | 366.1445546 | 0.65280317 |
| homeostatic | 9dpa | 978.6664494 | 1406.48791 | 1192.57718 | 0.52441266 |
| homeostatic | 9dpa | 28.42435986 | 88.62271798 | 58.52353892 | 1.633079346 |
| homeostatic | 9dpa | 0 | 62.03441875 | 31.01720937 | 8.34569754 |
| homeostatic | 9dpa | 7.0943476 | 41.22537509 | 24.15986134 | 2.5385757 |
| homeostatic | 9dpa | 854.5695775 | 1969.47708 | 1412.023329 | 1.205175102 |
| homeostatic | 9dpa | 62.11198064 | 146.9700369 | 104.5410088 | 1.241495807 |
| homeostatic | 9dpa | 121.9176955 | 66.50499866 | 94.21134707 | -0.883205168 |
| homeostatic | 9dpa | 271.280213 | 512.3421867 | 391.8111999 | 0.917531359 |
| homeostatic | 9dpa | 23.3022888 | 76.13005335 | 49.71617108 | 1.713869254 |
| homeostatic | 9dpa | 836.383799 | 555.6132299 | 695.9985144 | -0.593662622 |
| homeostatic | 9dpa | 102.5053442 | 62.75076952 | 82.62805688 | -0.721640319 |
| homeostatic | 9dpa | 264.2116624 | 178.8266554 | 221.5191589 | -0.566820352 |
| homeostatic | 9dpa | 57.2408111 | 109.6691136 | 83.45496237 | 0.937710976 |
| homeostatic | 9dpa | 2315.875344 | 1461.312321 | 1888.593832 | -0.664660638 |
| homeostatic | 9dpa | 91.47483305 | 226.7121914 | 159.0935122 | 1.311405031 |
| homeostatic | 9dpa | 0 | 63.81158233 | 31.90579117 | 8.386595165 |
| homeostatic | 9dpa | 0 | 62.1568433 | 31.07842165 | 8.348429643 |
| homeostatic | 9dpa | 301.4746706 | 243.7292179 | 272.6019443 | -0.308487731 |
| homeostatic | 9dpa | 133.3517956 | 190.6896609 | 162.0207282 | 0.517642013 |
| homeostatic | 9dpa | 1014.037543 | 1262.600039 | 1138.318791 | 0.31865639 |
| homeostatic | 9dpa | 142.4330798 | 66.87329592 | 104.6531879 | -1.098973864 |
| homeostatic | 9dpa | 94.83524916 | 170.0782333 | 132.4567412 | 0.839298201 |
| homeostatic | 9dpa | 608.0880745 | 461.7172369 | 534.9026557 | -0.396160935 |
| homeostatic | 9dpa | 205.4409507 | 324.5155601 | 264.9782554 | 0.663131042 |
| homeostatic | 9dpa | 1990.620749 | 1718.745552 | 1854.68315 | -0.213251201 |
| homeostatic | 9dpa | 147.4995234 | 61.45994391 | 104.4797336 | -1.271211388 |
| homeostatic | 9dpa | 393.1712533 | 835.2558998 | 614.2135765 | 1.088045296 |
| homeostatic | 9dpa | 19.5108904 | 49.57184117 | 34.54136578 | 1.348291234 |
| homeostatic | 9dpa | 2.82867733 | 28.7485315 | 15.78860441 | 3.337999635 |
| homeostatic | 9dpa | 532.4110108 | 410.6368689 | 471.5239399 | -0.378691634 |
| homeostatic | 9dpa | 1415.381166 | 1129.868686 | 1272.624926 | -0.325394875 |
| homeostatic | 9dpa | 0 | 77.47678537 | 38.73839268 | 8.664965594 |
| homeostatic | 9dpa | 1592.892402 | 2105.349054 | 1849.120728 | 0.40107655 |
| homeostatic | 9dpa | 77497.84625 | 91370.88459 | 84434.36542 | 0.237604176 |
| homeostatic | 9dpa | 936.2279412 | 778.5235893 | 857.3757652 | -0.26533133 |
| homeostatic | 9dpa | 87.90274169 | 54.9658949 | 71.43431829 | -0.682302117 |
| homeostatic | 9dpa | 21.05368335 | 62.77458953 | 41.91413644 | 1.582035543 |
| homeostatic | 9dpa | 320.3853479 | 236.6027776 | 278.4940628 | -0.439463297 |
| homeostatic | 9dpa | 1911.35675 | 2627.065744 | 2269.211247 | 0.459159911 |

| | | | | | |
|---|---|---|---|---|---|
| homeostatic | 9dpa | 66.5747331 | 106.5838333 | 86.5792832 | 0.689850478 |
| homeostatic | 9dpa | 0 | 64.23692612 | 32.11846306 | 8.395476307 |
| homeostatic | 9dpa | 260.3088767 | 110.9106592 | 185.609768 | -1.233289773 |
| homeostatic | 9dpa | 84.55066046 | 131.2177852 | 107.8842228 | 0.637428308 |
| homeostatic | 9dpa | 59.56165931 | 0 | 29.78082965 | -8.427248623 |
| homeostatic | 9dpa | 501.2315599 | 847.4293898 | 674.3304749 | 0.758248917 |
| homeostatic | 9dpa | 57.93438252 | 26.14045677 | 42.03741964 | -1.120933721 |
| homeostatic | 9dpa | 381.1796591 | 469.9636076 | 425.5716334 | 0.304851502 |
| homeostatic | 9dpa | 457.0260544 | 629.9540392 | 543.4900468 | 0.46411145 |
| homeostatic | 9dpa | 1260.215198 | 937.9741234 | 1099.094661 | -0.427295726 |
| homeostatic | 9dpa | 12.31401539 | 35.68858941 | 24.0013024 | 1.518692307 |
| homeostatic | 9dpa | 4873.269305 | 7285.107298 | 6079.188302 | 0.580112087 |
| homeostatic | 9dpa | 0 | 61.88059107 | 30.94029554 | 8.342199774 |
| homeostatic | 9dpa | 53.12798954 | 25.64231848 | 39.38515401 | -1.052786689 |
| homeostatic | 9dpa | 0 | 64.02538822 | 32.01269411 | 8.391028465 |
| homeostatic | 9dpa | 1068.841832 | 1698.081012 | 1383.461422 | 0.667287773 |
| homeostatic | 9dpa | 571.4927436 | 463.4308627 | 517.4618032 | -0.301008885 |
| homeostatic | 9dpa | 1008.151317 | 518.340465 | 763.2458908 | -0.961958907 |
| homeostatic | 9dpa | 4029.104358 | 5349.254082 | 4689.17922 | 0.409007473 |
| homeostatic | 9dpa | 442.5539112 | 337.4452203 | 389.9995658 | -0.392773804 |
| homeostatic | 9dpa | 6.415417229 | 33.79283425 | 20.10412574 | 2.398276071 |
| homeostatic | 9dpa | 451.5875544 | 985.832949 | 718.7102517 | 1.125882979 |
| homeostatic | 9dpa | 1095.262079 | 778.3990353 | 936.8305573 | -0.494079268 |
| homeostatic | 9dpa | 997.1952468 | 1187.068286 | 1092.131767 | 0.250121006 |
| homeostatic | 9dpa | 327.7784993 | 570.6291895 | 449.2038444 | 0.801291329 |
| homeostatic | 9dpa | 576.4777301 | 453.2888082 | 514.8832691 | -0.341975093 |
| homeostatic | 9dpa | 620.9666727 | 353.4630102 | 487.2148414 | -0.815609706 |
| homeostatic | 9dpa | 24478.51816 | 13438.234 | 18958.37608 | -0.865236104 |
| homeostatic | 9dpa | 79.63720136 | 202.4190718 | 141.0281366 | 1.346700987 |
| homeostatic | 9dpa | 59.11432281 | 0 | 29.55716141 | -8.416285468 |
| homeostatic | 9dpa | 7975.482457 | 11563.52019 | 9769.501323 | 0.536117552 |
| homeostatic | 9dpa | 536.1886059 | 375.7868945 | 455.9877502 | -0.511205315 |
| homeostatic | 9dpa | 939.9542706 | 1118.818544 | 1029.386407 | 0.254985591 |
| homeostatic | 9dpa | 5.203718176 | 32.60628666 | 18.90500242 | 2.654801042 |
| homeostatic | 9dpa | 333.2675573 | 194.4132896 | 263.8404234 | -0.771736507 |
| homeostatic | 9dpa | 20.21361891 | 91.33403372 | 55.77382631 | 2.176276155 |
| homeostatic | 9dpa | 148.1970347 | 207.3227246 | 177.7598796 | 0.482641161 |
| homeostatic | 9dpa | 315.929031 | 432.4491542 | 374.1890926 | 0.458207415 |
| homeostatic | 9dpa | 81.41269577 | 276.7662324 | 179.0894641 | 1.762962886 |
| homeostatic | 9dpa | 1726.75652 | 2351.880575 | 2039.318548 | 0.446502283 |
| homeostatic | 9dpa | 171.8012489 | 342.7866485 | 257.2939487 | 0.994591 |
| homeostatic | 9dpa | 442.342039 | 181.3766578 | 311.8593484 | -1.287993664 |
| homeostatic | 9dpa | 8302.729498 | 11068.84566 | 9685.787581 | 0.415020257 |
| homeostatic | 9dpa | 370.8748084 | 224.8533594 | 297.8640839 | -0.724997189 |
| homeostatic | 9dpa | 546.1776322 | 343.3911099 | 444.784371 | -0.669959628 |

| | | | | | |
|---|---|---|---|---|---|
| homeostatic | 9dpa | 64.08127216 | 0 | 32.04063608 | -8.532798922 |
| homeostatic | 9dpa | 14.5202393 | 40.56221268 | 27.54122599 | 1.480402993 |
| homeostatic | 9dpa | 329.5403521 | 614.1692142 | 471.8547831 | 0.896719657 |
| homeostatic | 9dpa | 73.05943161 | 0 | 36.52971581 | -8.722046538 |
| homeostatic | 9dpa | 282.2315474 | 69.40622143 | 175.8188844 | -2.019431323 |
| homeostatic | 9dpa | 143.1400091 | 274.4721658 | 208.8060875 | 0.94473318 |
| homeostatic | 9dpa | 86.09655206 | 264.2395864 | 175.1680692 | 1.619321755 |
| homeostatic | 9dpa | 739.3669408 | 469.6462375 | 604.5065892 | -0.655433362 |
| homeostatic | 9dpa | 8.045970497 | 113.854576 | 60.95027324 | 3.821976034 |
| homeostatic | 9dpa | 9.035013799 | 34.00836643 | 21.52169011 | 1.90993613 |
| homeostatic | 9dpa | 15.77342384 | 109.7823075 | 62.77786565 | 2.80497193 |
| homeostatic | 9dpa | 757.8524533 | 553.3506179 | 655.6015356 | -0.451957131 |
| homeostatic | 9dpa | 236.459367 | 86.19779202 | 161.3285795 | -1.453996832 |
| homeostatic | 9dpa | 96.00132211 | 170.9918438 | 133.4965829 | 0.836634855 |
| homeostatic | 9dpa | 152.4972672 | 89.49979801 | 120.9985326 | -0.763419151 |
| homeostatic | 9dpa | 436.7697192 | 923.2492044 | 680.0094618 | 1.078642877 |
| homeostatic | 9dpa | 342.1431516 | 611.0914012 | 476.6172764 | 0.837312921 |
| homeostatic | 9dpa | 144.7146295 | 72.46466764 | 108.5896486 | -0.999271572 |
| homeostatic | 9dpa | 116.6531431 | 72.19235053 | 94.4227468 | -0.698345228 |
| homeostatic | 9dpa | 0 | 66.82582694 | 33.41291347 | 8.451822773 |
| homeostatic | 9dpa | 1104.501076 | 1268.602699 | 1186.551887 | 0.199958757 |
| homeostatic | 9dpa | 132.8082581 | 91.4468126 | 112.1275354 | -0.549068927 |
| homeostatic | 9dpa | 62.72511937 | 0 | 31.36255968 | -8.501604851 |
| homeostatic | 9dpa | 291.4298302 | 217.2063631 | 254.3180967 | -0.429887156 |
| homeostatic | 9dpa | 536.431686 | 372.7695156 | 454.6006008 | -0.528807784 |
| homeostatic | 9dpa | 115.5776528 | 70.47051293 | 93.02408289 | -0.727347492 |
| homeostatic | 9dpa | 587.4404726 | 778.548858 | 682.9946653 | 0.405597205 |
| homeostatic | 9dpa | 73.00574476 | 2.030472137 | 37.51810845 | -5.189985852 |
| homeostatic | 9dpa | 401.981924 | 615.4611437 | 508.7215338 | 0.616806308 |
| homeostatic | 9dpa | 62.54237509 | 0 | 31.27118755 | -8.497408874 |
| homeostatic | 9dpa | 146.3580351 | 98.71818254 | 122.5381088 | -0.577858609 |
| homeostatic | 9dpa | 26.24564352 | 74.9486134 | 50.59712846 | 1.522160447 |
| homeostatic | 9dpa | 495.3578042 | 280.7863508 | 388.0720775 | -0.821128997 |
| homeostatic | 9dpa | 852.813016 | 1096.264818 | 974.538917 | 0.36295514 |
| homeostatic | 9dpa | 469.016955 | 355.7183792 | 412.3676671 | -0.406241445 |
| homeostatic | 9dpa | 1091.082704 | 783.5667777 | 937.3247408 | -0.479494447 |
| homeostatic | 9dpa | 585.066163 | 415.8884299 | 500.4772964 | -0.496704293 |
| homeostatic | 9dpa | 7.180290931 | 84.46611065 | 45.82320079 | 3.545850416 |
| homeostatic | 9dpa | 76.852916 | 112.1581159 | 94.50551593 | 0.548186726 |
| homeostatic | 9dpa | 42.94464837 | 120.6609391 | 81.80279374 | 1.489883703 |
| homeostatic | 9dpa | 18.27814538 | 64.88414388 | 41.58114463 | 1.835872435 |
| homeostatic | 9dpa | 265.5350399 | 363.5551352 | 314.5450875 | 0.450572983 |
| homeostatic | 9dpa | 29.85276954 | 56.50609433 | 43.17943194 | 0.931273333 |
| homeostatic | 9dpa | 1803.612138 | 2066.95159 | 1935.281864 | 0.196251533 |
| homeostatic | 9dpa | 509.1646108 | 620.9827538 | 565.0736823 | 0.289372222 |

| | | | | | |
|---|---|---|---|---|---|
| homeostatic | 9dpa | 376.5522135 | 236.930512 | 306.7413627 | -0.673929473 |
| homeostatic | 9dpa | 65.18887738 | 106.3320465 | 85.76046196 | 0.702685261 |
| homeostatic | 9dpa | 480.2085062 | 925.681258 | 702.9448821 | 0.947026775 |
| homeostatic | 9dpa | 62.75780978 | 34.31966654 | 48.53873816 | -0.858004216 |
| homeostatic | 9dpa | 143.0432248 | 90.29067484 | 116.6669498 | -0.661236508 |
| homeostatic | 9dpa | 10.95460118 | 50.62147708 | 30.78803913 | 2.211817318 |
| homeostatic | 9dpa | 266.9345121 | 337.3736666 | 302.1540894 | 0.335256471 |
| homeostatic | 9dpa | 92.07004282 | 214.5651984 | 153.3176206 | 1.222813734 |
| homeostatic | 9dpa | 1225.627191 | 920.2503396 | 1072.938765 | -0.41486167 |
| homeostatic | 9dpa | 2119.698116 | 2581.13667 | 2350.417393 | 0.284175116 |
| homeostatic | 9dpa | 109.1285566 | 67.81857885 | 88.47356773 | -0.705960282 |
| homeostatic | 9dpa | 484.8656397 | 640.2803907 | 562.5730152 | 0.403406948 |
| homeostatic | 9dpa | 315.6653202 | 486.4675497 | 401.0664349 | 0.628474213 |
| homeostatic | 9dpa | 65.86016451 | 32.19410035 | 49.02713243 | -1.043262397 |
| homeostatic | 9dpa | 0 | 75.74815939 | 37.8740797 | 8.633025127 |
| homeostatic | 9dpa | 13.5473695 | 44.30252649 | 28.924948 | 1.719497848 |
| homeostatic | 9dpa | 7607.090757 | 5640.59935 | 6623.845053 | -0.431700462 |
| homeostatic | 9dpa | 125.119337 | 76.1791962 | 100.6492666 | -0.718803248 |
| homeostatic | 9dpa | 61.38895919 | 0 | 30.6944796 | -8.470544641 |
| homeostatic | 9dpa | 1017.421927 | 1310.820423 | 1164.121175 | 0.367103649 |
| homeostatic | 9dpa | 86.83570909 | 53.38943899 | 70.11257404 | -0.710933979 |
| homeostatic | 9dpa | 1208.659158 | 943.7176913 | 1076.188425 | -0.354930636 |
| homeostatic | 9dpa | 1978.56222 | 1394.34576 | 1686.45399 | -0.505191313 |
| homeostatic | 9dpa | 55.71144341 | 0 | 27.85572171 | -8.330975339 |
| homeostatic | 9dpa | 382.2701815 | 458.4778096 | 420.3739955 | 0.266693006 |
| homeostatic | 9dpa | 398.6398549 | 281.4872657 | 340.0635603 | -0.494450578 |
| homeostatic | 9dpa | 339.7850197 | 263.276835 | 301.5309274 | -0.368058814 |
| homeostatic | 9dpa | 121.6738559 | 84.82477093 | 103.2493134 | -0.534792391 |
| homeostatic | 9dpa | 1164.884941 | 828.8079467 | 996.846444 | -0.491217809 |
| homeostatic | 9dpa | 182.3314762 | 41.06684023 | 111.6991582 | -2.152655022 |
| homeostatic | 9dpa | 681.5578651 | 336.9235063 | 509.2406857 | -1.017989385 |
| homeostatic | 9dpa | 59.38146066 | 0 | 29.69073033 | -8.422493463 |
| homeostatic | 9dpa | 59.26315549 | 0 | 29.63157775 | -8.419744531 |
| homeostatic | 9dpa | 590.8446153 | 476.6267949 | 533.7357051 | -0.310443415 |
| homeostatic | 9dpa | 707.9954885 | 459.4435811 | 583.7195348 | -0.626431664 |
| homeostatic | 9dpa | 280.545684 | 189.7049151 | 235.1252996 | -0.55595252 |
| homeostatic | 9dpa | 357.2775698 | 503.1839653 | 430.2307675 | 0.494132217 |
| homeostatic | 9dpa | 0 | 56.77977265 | 28.38988633 | 8.217810944 |
| homeostatic | 9dpa | 0 | 56.77977265 | 28.38988633 | 8.217810944 |
| homeostatic | 9dpa | 0 | 56.77977265 | 28.38988633 | 8.217810944 |
| homeostatic | 9dpa | 0 | 56.77977265 | 28.38988633 | 8.217810944 |
| homeostatic | 9dpa | 1143.454975 | 902.6140883 | 1023.034532 | -0.343501935 |
| homeostatic | 9dpa | 806.9542429 | 688.5467955 | 747.7505192 | -0.228718458 |
| homeostatic | 9dpa | 0 | 255.1009457 | 127.5504729 | 10.38490324 |
| homeostatic | 9dpa | 336.7167724 | 216.2142597 | 276.4655161 | -0.640731807 |

| | | | | | |
|---|---|---|---|---|---|
| homeostatic | 9dpa | 406.0026761 | 611.0201033 | 508.5113897 | 0.591935396 |
| homeostatic | 9dpa | 108.0243275 | 55.58207957 | 81.80320353 | -0.938654404 |
| homeostatic | 9dpa | 692.5320606 | 242.5682533 | 467.5501569 | -1.51191179 |
| homeostatic | 9dpa | 680471.9863 | 418970.7407 | 549721.3635 | -0.699683772 |
| homeostatic | 9dpa | 11.49902567 | 111.1264804 | 61.31275304 | 3.276172094 |
| homeostatic | 9dpa | 258.8932837 | 331.5360134 | 295.2146485 | 0.35602104 |
| homeostatic | 9dpa | 366.0887581 | 268.1697858 | 317.129272 | -0.451392611 |
| homeostatic | 9dpa | 0 | 63.2964468 | 31.6482234 | 8.374589628 |
| homeostatic | 9dpa | 268.5471883 | 157.0759828 | 212.8115856 | -0.769477796 |
| homeostatic | 9dpa | 81.55424845 | 135.1465185 | 108.3503835 | 0.736550923 |
| homeostatic | 9dpa | 23.63966157 | 59.5589422 | 41.59930188 | 1.320142013 |
| homeostatic | 9dpa | 204.0959804 | 85.59206398 | 144.8440222 | -1.249989365 |
| homeostatic | 9dpa | 51.84079902 | 20.22334648 | 36.03207275 | -1.364102239 |
| homeostatic | 9dpa | 53.53125373 | 0 | 26.76562687 | -8.273322167 |
| homeostatic | 9dpa | 613.483996 | 311.8562293 | 462.6701126 | -0.976887196 |
| homeostatic | 9dpa | 1160.530621 | 940.9552903 | 1050.742956 | -0.302825316 |
| homeostatic | 9dpa | 96.08074801 | 177.1894409 | 136.6350944 | 0.883230609 |
| homeostatic | 9dpa | 170.6967459 | 101.5315202 | 136.114133 | -0.750564004 |
| homeostatic | 9dpa | 532.0443847 | 357.2945152 | 444.6694499 | -0.579718014 |
| homeostatic | 9dpa | 3686.681786 | 3175.213841 | 3430.947814 | -0.215421423 |
| homeostatic | 9dpa | 59.9182328 | 26.61206152 | 43.26514716 | -1.180417763 |
| homeostatic | 9dpa | 3.381381939 | 27.98744647 | 15.6844142 | 3.045956842 |
| homeostatic | 9dpa | 55.27611192 | 0 | 27.63805596 | -8.319329379 |
| homeostatic | 9dpa | 100.1745739 | 22.42925907 | 61.30191648 | -2.166779264 |
| homeostatic | 9dpa | 125.9434451 | 3.172365239 | 64.55790518 | -5.248559293 |
| homeostatic | 9dpa | 71.95979164 | 0 | 35.97989582 | -8.69965226 |
| homeostatic | 9dpa | 822.6892144 | 637.7047101 | 730.1969623 | -0.371514145 |
| homeostatic | 9dpa | 6.667455763 | 151.9407745 | 79.30411513 | 4.519696084 |
| homeostatic | 9dpa | 536.1935571 | 742.0299276 | 639.1117424 | 0.466766969 |
| homeostatic | 9dpa | 313.6604843 | 383.0345759 | 348.3475301 | 0.288548123 |
| homeostatic | 9dpa | 2238.037488 | 1623.096617 | 1930.567053 | -0.464360213 |
| homeostatic | 9dpa | 67.97496024 | 160.0576048 | 114.0162825 | 1.233103949 |
| homeostatic | 9dpa | 0 | 55.11000648 | 27.55500324 | 8.174772822 |
| homeostatic | 9dpa | 193.3956411 | 251.4531827 | 222.4244119 | 0.378199225 |
| homeostatic | 9dpa | 1310.902319 | 1589.69049 | 1450.296405 | 0.279497411 |
| homeostatic | 9dpa | 967.8231182 | 633.0817766 | 800.4524474 | -0.611519562 |
| homeostatic | 9dpa | 0 | 64.7677343 | 32.38386715 | 8.40734811 |
| homeostatic | 9dpa | 390.727804 | 276.9761876 | 333.8519958 | -0.50070981 |
| homeostatic | 9dpa | 97.0792931 | 193.5444757 | 145.3118844 | 0.995209261 |
| homeostatic | 9dpa | 1152.026665 | 582.9418945 | 867.4842795 | -0.982411535 |
| homeostatic | 9dpa | 900.1248781 | 705.7384601 | 802.9316691 | -0.351818456 |
| homeostatic | 9dpa | 35.89705818 | 114.8221664 | 75.35961231 | 1.674638901 |
| homeostatic | 9dpa | 55.8980024 | 0 | 27.9490012 | -8.335228103 |
| homeostatic | 9dpa | 44.33395096 | 4.460662063 | 24.39730651 | -3.339645406 |
| homeostatic | 9dpa | 54.95333381 | 0 | 27.47666691 | -8.310853583 |

| | | | | | |
|---|---|---|---|---|---|
| homeostatic | 9dpa | 54.95333381 | 0 | 27.47666691 | -8.310853583 |
| homeostatic | 9dpa | 197.955766 | 256.8926843 | 227.4242251 | 0.382527303 |
| homeostatic | 9dpa | 1108.33153 | 1522.751102 | 1315.541316 | 0.459625261 |
| homeostatic | 9dpa | 1100.484162 | 710.9327132 | 905.7084374 | -0.629251922 |
| homeostatic | 9dpa | 1128.291337 | 919.8682568 | 1024.079797 | -0.296225506 |
| homeostatic | 9dpa | 421.5942828 | 274.8829706 | 348.2386267 | -0.616866166 |
| homeostatic | 9dpa | 1740.248616 | 2033.68204 | 1886.965328 | 0.224639269 |
| homeostatic | 9dpa | 82.83615747 | 252.5449442 | 167.6905508 | 1.607383143 |
| homeostatic | 9dpa | 348.8771097 | 461.5826296 | 405.2298696 | 0.404480811 |
| homeostatic | 9dpa | 54.22192328 | 0 | 27.11096164 | -8.291231391 |
| homeostatic | 9dpa | 54.22192328 | 0 | 27.11096164 | -8.291231391 |
| homeostatic | 9dpa | 54.22192328 | 0 | 27.11096164 | -8.291231391 |
| homeostatic | 9dpa | 33.67112223 | 85.36481751 | 59.51796987 | 1.349890412 |
| homeostatic | 9dpa | 0 | 74.7280888 | 37.3640444 | 8.613423581 |
| homeostatic | 9dpa | 0 | 53.30099712 | 26.65049856 | 8.126795418 |
| homeostatic | 9dpa | 78.84693361 | 49.19641756 | 64.02167558 | -0.691045451 |
| homeostatic | 9dpa | 22.56772364 | 45.50397224 | 34.03584794 | 1.015749646 |
| homeostatic | 9dpa | 14.49439022 | 62.93383197 | 38.7141111 | 2.127100014 |
| homeostatic | 9dpa | 0 | 73.98913931 | 36.99456966 | 8.598308571 |
| homeostatic | 9dpa | 0 | 62.65260191 | 31.32630096 | 8.358613737 |
| homeostatic | 9dpa | 716.7526458 | 503.5448724 | 610.1487591 | -0.507669301 |
| homeostatic | 9dpa | 52.00187276 | 0 | 26.00093638 | -8.231203165 |
| homeostatic | 9dpa | 5492.962388 | 7007.135587 | 6250.048988 | 0.351374237 |
| homeostatic | 9dpa | 329.6787141 | 192.9105052 | 261.2946096 | -0.76476738 |
| homeostatic | 9dpa | 53.69894727 | 0 | 26.84947363 | -8.277568722 |
| homeostatic | 9dpa | 46.90207851 | 20.58719596 | 33.74463723 | -1.180207959 |
| homeostatic | 9dpa | 24.80519129 | 49.42492439 | 37.11505784 | 1.010437522 |
| homeostatic | 9dpa | 52.97806349 | 82.75582886 | 67.86694617 | 0.646809125 |
| homeostatic | 9dpa | 1251.06311 | 2700.562307 | 1975.812709 | 1.11059582 |
| homeostatic | 9dpa | 2782.152253 | 1375.42723 | 2078.789742 | -1.016019818 |
| homeostatic | 9dpa | 616.6804222 | 786.0543772 | 701.3673997 | 0.353752823 |
| homeostatic | 9dpa | 2278.618146 | 1988.777747 | 2133.697946 | -0.197104747 |
| homeostatic | 9dpa | 498.3987909 | 314.3325699 | 406.3656804 | -0.667434801 |
| homeostatic | 9dpa | 28.83818795 | 84.55400402 | 56.69609599 | 1.554594331 |
| homeostatic | 9dpa | 11.7480179 | 45.67925541 | 28.71363666 | 1.959616892 |
| homeostatic | 9dpa | 56.30683157 | 109.1277871 | 82.71730931 | 0.963911078 |
| homeostatic | 9dpa | 53.01722163 | 28.00794003 | 40.51258083 | -0.894649679 |
| homeostatic | 9dpa | 295.0683857 | 108.6249931 | 201.8466894 | -1.448728585 |
| homeostatic | 9dpa | 52.42721943 | 0 | 26.21360971 | -8.243325918 |
| homeostatic | 9dpa | 727.1923509 | 511.7545752 | 619.473463 | -0.508492959 |
| homeostatic | 9dpa | 74.28897523 | 27.90632689 | 51.09765106 | -1.437872134 |
| homeostatic | 9dpa | 1136.624901 | 1381.083747 | 1258.854324 | 0.280570827 |
| homeostatic | 9dpa | 1839.326093 | 2313.360865 | 2076.343479 | 0.332543093 |
| homeostatic | 9dpa | 709.5821332 | 495.4303943 | 602.5062637 | -0.52026421 |
| homeostatic | 9dpa | 0 | 60.5839139 | 30.29195695 | 8.310112978 |

| | | | | | |
|---|---|---|---|---|---|
| homeostatic | 9dpa | 73.48971799 | 40.06464771 | 56.77718285 | -0.889016976 |
| homeostatic | 9dpa | 178.1147079 | 128.8580524 | 153.4863801 | -0.462011587 |
| homeostatic | 9dpa | 283.5429159 | 511.2742702 | 397.408593 | 0.85331798 |
| homeostatic | 9dpa | 165.1474217 | 367.1611144 | 266.1542681 | 1.154150154 |
| homeostatic | 9dpa | 763.7640433 | 1339.178889 | 1051.471466 | 0.810803862 |
| homeostatic | 9dpa | 384.9165394 | 535.1272421 | 460.0218908 | 0.475898079 |
| homeostatic | 9dpa | 1226.079859 | 972.8224304 | 1099.451145 | -0.335473547 |
| homeostatic | 9dpa | 0 | 62.25439478 | 31.12719739 | 8.349390983 |
| homeostatic | 9dpa | 59.06984983 | 0 | 29.53492492 | -8.415179468 |
| homeostatic | 9dpa | 107.0564729 | 66.66636392 | 86.86141839 | -0.695395029 |
| homeostatic | 9dpa | 191.1062004 | 319.8288912 | 255.4675458 | 0.745480942 |
| homeostatic | 9dpa | 9298.509984 | 6971.087786 | 8134.798885 | -0.415770611 |
| homeostatic | 9dpa | 70.30937243 | 33.83396935 | 52.07167089 | -1.067467194 |
| homeostatic | 9dpa | 415.5943145 | 527.3655879 | 471.4799512 | 0.347591373 |
| homeostatic | 9dpa | 234.5957351 | 514.3401835 | 374.4679593 | 1.132978273 |
| homeostatic | 9dpa | 264.8071265 | 400.2819332 | 332.5445298 | 0.592528622 |
| homeostatic | 9dpa | 0 | 301.1890763 | 150.5945381 | 10.62434616 |
| homeostatic | 9dpa | 97.26587333 | 172.1503387 | 134.708106 | 0.822051946 |
| homeostatic | 9dpa | 952.3165284 | 1157.456442 | 1054.886485 | 0.281038196 |
| homeostatic | 9dpa | 0 | 55.02708705 | 27.51354352 | 8.172067156 |
| homeostatic | 9dpa | 444.7287598 | 365.5519196 | 405.1403397 | -0.275739613 |
| homeostatic | 9dpa | 32.1250094 | 214.2233352 | 123.1741723 | 2.738213411 |
| homeostatic | 9dpa | 1829.701299 | 2253.117038 | 2041.409169 | 0.301967404 |
| homeostatic | 9dpa | 558.0815467 | 423.3705824 | 490.7260646 | -0.40057122 |
| homeostatic | 9dpa | 34.77166334 | 332.6880031 | 183.7298332 | 3.260710961 |
| homeostatic | 9dpa | 15.20697857 | 49.05102114 | 32.12899986 | 1.688894443 |
| homeostatic | 9dpa | 136.1236346 | 83.54091141 | 109.832273 | -0.708086928 |
| homeostatic | 9dpa | 1636.517384 | 767.4409962 | 1201.97919 | -1.092558043 |
| homeostatic | 9dpa | 4116.800191 | 4972.04023 | 4544.42021 | 0.272622369 |
| homeostatic | 9dpa | 1479.709377 | 1237.51776 | 1358.613568 | -0.260430683 |
| homeostatic | 9dpa | 50.70742679 | 0 | 25.3537134 | -8.195068111 |
| homeostatic | 9dpa | 79.70954586 | 48.0606005 | 63.88507318 | -0.715515394 |
| homeostatic | 9dpa | 2555.828924 | 3122.489544 | 2839.159234 | 0.288754665 |
| homeostatic | 9dpa | 0 | 57.46729037 | 28.73364518 | 8.234859385 |
| homeostatic | 9dpa | 744.7468231 | 1242.459633 | 993.603228 | 0.738050405 |
| homeostatic | 9dpa | 0 | 59.17802561 | 29.5890128 | 8.277993499 |
| homeostatic | 9dpa | 491.4945225 | 682.3512474 | 586.922885 | 0.475236369 |
| homeostatic | 9dpa | 6025.47661 | 5227.784621 | 5626.630616 | -0.204346729 |
| homeostatic | 9dpa | 239.8185121 | 89.10915598 | 164.4638341 | -1.423285176 |
| homeostatic | 9dpa | 706.7401422 | 578.8257344 | 642.7829383 | -0.293609047 |
| homeostatic | 9dpa | 473.0597407 | 306.5121089 | 389.7859248 | -0.628832456 |
| homeostatic | 9dpa | 25.90796479 | 59.72666756 | 42.81731617 | 1.196260832 |
| homeostatic | 9dpa | 21.30866557 | 62.44728153 | 41.87797355 | 1.54016397 |
| homeostatic | 9dpa | 1192.234645 | 726.9140358 | 959.5743405 | -0.713073171 |
| homeostatic | 9dpa | 28.90097857 | 66.57701406 | 47.73899632 | 1.201609906 |

| | | | | | |
|---|---|---|---|---|---|
| homeostatic | 9dpa | 105.2063789 | 37.6688162 | 71.43759752 | -1.482497139 |
| homeostatic | 9dpa | 211.7676921 | 147.8697312 | 179.8187116 | -0.516329911 |
| homeostatic | 9dpa | 0 | 55.57338466 | 27.78669233 | 8.185835922 |
| homeostatic | 9dpa | 68011.07353 | 86926.36025 | 77468.71689 | 0.354051571 |
| homeostatic | 9dpa | 4115.607811 | 5918.714257 | 5017.161034 | 0.52464967 |
| homeostatic | 9dpa | 104.6571946 | 156.3467714 | 130.501983 | 0.583103373 |
| homeostatic | 9dpa | 50.22018767 | 0 | 25.11009383 | -8.180964489 |
| homeostatic | 9dpa | 0 | 62.55934795 | 31.27967397 | 8.356245039 |
| homeostatic | 9dpa | 75.68623902 | 24.07087178 | 49.8785554 | -1.634817088 |
| homeostatic | 9dpa | 62.7252198 | 148.5722747 | 105.6487472 | 1.241377325 |
| homeostatic | 9dpa | 353.122231 | 432.2651962 | 392.6937136 | 0.294807319 |
| homeostatic | 9dpa | 868.3870756 | 1265.344797 | 1066.865937 | 0.543762788 |
| homeostatic | 9dpa | 53.67923587 | 0 | 26.83961794 | -8.277368743 |
| homeostatic | 9dpa | 499.8989728 | 350.5186816 | 425.2088272 | -0.518068538 |
| homeostatic | 9dpa | 369.9263901 | 220.0843483 | 295.0053692 | -0.745904296 |
| homeostatic | 9dpa | 272.8318155 | 359.7474435 | 316.2896295 | 0.403005268 |
| homeostatic | 9dpa | 541.6001201 | 823.6681527 | 682.6341364 | 0.604457274 |
| homeostatic | 9dpa | 4062.977914 | 5502.22846 | 4782.603187 | 0.437788074 |
| homeostatic | 9dpa | 589.6342414 | 310.5863338 | 450.1102876 | -0.92832627 |
| homeostatic | 9dpa | 2911.050048 | 3634.931545 | 3272.990796 | 0.321225548 |
| homeostatic | 9dpa | 236.6054677 | 511.9202211 | 374.2628444 | 1.115139232 |
| homeostatic | 9dpa | 13.49136135 | 80.48654201 | 46.98895168 | 2.582584276 |
| homeostatic | 9dpa | 9417.813441 | 11217.28485 | 10317.54914 | 0.252052542 |
| homeostatic | 9dpa | 103.2319783 | 56.25527156 | 79.74362494 | -0.862588201 |
| homeostatic | 9dpa | 44.05731651 | 112.799487 | 78.42840178 | 1.352640257 |
| homeostatic | 9dpa | 55.96761928 | 0 | 27.98380964 | -8.336931083 |
| homeostatic | 9dpa | 146.9667847 | 256.7104059 | 201.8385953 | 0.803698856 |
| homeostatic | 9dpa | 12145.82552 | 15814.63147 | 13980.22849 | 0.381024074 |
| homeostatic | 9dpa | 0 | 52.54177101 | 26.2708855 | 8.105485935 |
| homeostatic | 9dpa | 0 | 75.42481862 | 37.71240931 | 8.626512407 |
| homeostatic | 9dpa | 1162.208901 | 784.5982207 | 973.4035606 | -0.568317575 |
| homeostatic | 9dpa | 135.8107203 | 200.0048114 | 167.9077658 | 0.555687864 |
| homeostatic | 9dpa | 17921.15806 | 23255.08359 | 20588.12083 | 0.376024508 |
| homeostatic | 9dpa | 235.5108452 | 119.9017736 | 177.7063094 | -0.97610922 |
| homeostatic | 9dpa | 320.7484141 | 487.7973862 | 404.2729002 | 0.604745036 |
| homeostatic | 9dpa | 208.10266 | 0 | 104.05133 | -10.23186109 |
| homeostatic | 9dpa | 42.74222927 | 14.2151245 | 28.47867689 | -1.546500473 |
| homeostatic | 9dpa | 593.8721796 | 420.7965644 | 507.334372 | -0.498631267 |
| homeostatic | 9dpa | 33.59815905 | 98.57606249 | 66.08711077 | 1.554410182 |
| homeostatic | 9dpa | 658.1586889 | 456.0310461 | 557.0948675 | -0.531136053 |
| homeostatic | 9dpa | 952.7176314 | 1390.016522 | 1171.367077 | 0.546164069 |
| homeostatic | 9dpa | 50.00694067 | 0 | 25.00347034 | -8.174900015 |
| homeostatic | 9dpa | 0 | 53.73812212 | 26.86906106 | 8.137756048 |
| homeostatic | 9dpa | 1044.474766 | 1634.82523 | 1339.649998 | 0.647083689 |
| homeostatic | 9dpa | 272.1925712 | 138.809437 | 205.5010041 | -0.969890155 |

| | | | | | |
|---|---|---|---|---|---|
| homeostatic | 9dpa | 78.31845631 | 114.4134408 | 96.36594854 | 0.55768305 |
| homeostatic | 9dpa | 55.72151539 | 0 | 27.86075769 | -8.330903597 |
| homeostatic | 9dpa | 205.9606592 | 259.1939485 | 232.5773038 | 0.329836705 |
| homeostatic | 9dpa | 0 | 58.34889375 | 29.17444687 | 8.256124654 |
| homeostatic | 9dpa | 256.5259485 | 136.2866798 | 196.4063141 | -0.917318705 |
| homeostatic | 9dpa | 51.35834965 | 0 | 25.67917482 | -8.213007478 |
| homeostatic | 9dpa | 32.2567826 | 96.2613315 | 64.25905705 | 1.575456169 |
| homeostatic | 9dpa | 12.52796184 | 33.29609694 | 22.91202939 | 1.397013026 |
| homeostatic | 9dpa | 52.9380842 | 170.1992023 | 111.5686432 | 1.681054882 |
| homeostatic | 9dpa | 2717.38289 | 3568.033839 | 3142.708364 | 0.392884516 |
| homeostatic | 9dpa | 1075.672751 | 1821.335562 | 1448.504156 | 0.760755783 |
| homeostatic | 9dpa | 175.6331465 | 120.6414598 | 148.1373032 | -0.548668226 |
| homeostatic | 9dpa | 420.6377948 | 930.6805488 | 675.6591718 | 1.144793557 |
| homeostatic | 9dpa | 2185.040559 | 1293.469594 | 1739.255076 | -0.757232005 |
| homeostatic | 9dpa | 53.79921692 | 0 | 26.89960846 | -8.280129751 |
| homeostatic | 9dpa | 49.10981627 | 86.65298871 | 67.88140249 | 0.831261949 |
| homeostatic | 9dpa | 325.506234 | 387.031519 | 356.2688765 | 0.253010647 |
| homeostatic | 9dpa | 326.1078393 | 400.2019216 | 363.1548804 | 0.296125346 |
| homeostatic | 9dpa | 3286.340087 | 4241.167092 | 3763.75359 | 0.368734223 |
| homeostatic | 9dpa | 1929.049817 | 2321.857202 | 2125.453509 | 0.268022234 |
| homeostatic | 9dpa | 444.9570248 | 208.7654412 | 326.861233 | -1.08979003 |
| homeostatic | 9dpa | 162.412952 | 115.7436264 | 139.0782892 | -0.498841841 |
| homeostatic | 9dpa | 1169.372962 | 1428.911742 | 1299.142352 | 0.290466129 |
| homeostatic | 9dpa | 143.2380608 | 103.9458772 | 123.591969 | -0.464537867 |
| homeostatic | 9dpa | 0 | 49.8248088 | 24.9124044 | 8.029626062 |
| homeostatic | 9dpa | 149.4237477 | 103.5317968 | 126.4777722 | -0.529122192 |
| homeostatic | 9dpa | 1838.947972 | 2475.240947 | 2157.094459 | 0.429203744 |
| homeostatic | 9dpa | 81.8437934 | 115.4891142 | 98.66645378 | 0.493076074 |
| homeostatic | 9dpa | 14.91693003 | 57.11221083 | 36.01457043 | 1.939719929 |
| homeostatic | 9dpa | 952.268601 | 660.5881297 | 806.4283654 | -0.528522913 |
| homeostatic | 9dpa | 271.0641164 | 166.7771469 | 218.9206316 | -0.702499631 |
| homeostatic | 9dpa | 262.3023776 | 174.798794 | 218.5505858 | -0.588558481 |
| homeostatic | 9dpa | 202.4892334 | 139.3611476 | 170.9251905 | -0.539868794 |
| homeostatic | 9dpa | 185.2399751 | 128.5932782 | 156.9166267 | -0.53465666 |
| homeostatic | 9dpa | 93.11375841 | 55.48488066 | 74.29931953 | -0.75252491 |
| homeostatic | 9dpa | 657.7423713 | 779.6010523 | 718.6717118 | 0.246304795 |
| homeostatic | 9dpa | 147.5514817 | 88.36552833 | 117.958505 | -0.736890561 |
| homeostatic | 9dpa | 1977.975874 | 1638.487203 | 1808.231539 | -0.273204769 |
| homeostatic | 9dpa | 100.1497935 | 142.7292719 | 121.4395327 | 0.508745593 |
| homeostatic | 9dpa | 548.2058841 | 840.6217821 | 694.4138331 | 0.617316508 |
| homeostatic | 9dpa | 156.7158098 | 272.9307951 | 214.8233025 | 0.80502772 |
| homeostatic | 9dpa | 868.0991626 | 700.131612 | 784.1153873 | -0.313433296 |
| homeostatic | 9dpa | 173.5252379 | 117.2633553 | 145.3942966 | -0.576033622 |
| homeostatic | 9dpa | 44.12783726 | 75.54432687 | 59.83608207 | 0.769741074 |
| homeostatic | 9dpa | 18.25731147 | 78.2029659 | 48.23013869 | 2.106378761 |

| | | | | | |
|---|---|---|---|---|---|
| homeostatic | 9dpa | 343.7748909 | 488.2208069 | 415.9978489 | 0.507612482 |
| homeostatic | 9dpa | 2863.696209 | 3311.402691 | 3087.54945 | 0.210185658 |
| homeostatic | 9dpa | 0 | 57.81710984 | 28.90855492 | 8.24266826 |
| homeostatic | 9dpa | 50.89982886 | 0 | 25.44991443 | -8.200098355 |
| homeostatic | 9dpa | 0 | 52.01732182 | 26.00866091 | 8.090414975 |
| homeostatic | 9dpa | 0 | 54.25837514 | 27.12918757 | 8.151587594 |
| homeostatic | 9dpa | 300.7849012 | 375.4189288 | 338.101915 | 0.317761064 |
| homeostatic | 9dpa | 34.66155575 | 15.58470471 | 25.12313023 | -1.157689644 |
| homeostatic | 9dpa | 89.19569589 | 39.6128929 | 64.40429439 | -1.18055395 |
| homeostatic | 9dpa | 46.89826776 | 0 | 23.44913388 | -8.082112117 |
| homeostatic | 9dpa | 1108.161228 | 1461.870801 | 1285.016015 | 0.401106865 |
| homeostatic | 9dpa | 8.72596693 | 37.3275456 | 23.02675627 | 2.089283923 |
| homeostatic | 9dpa | 52.10641432 | 0 | 26.05320716 | -8.234003537 |
| homeostatic | 9dpa | 0 | 218.318055 | 109.1590275 | 10.16023527 |
| homeostatic | 9dpa | 453.4558913 | 171.558525 | 312.5072082 | -1.403032124 |
| homeostatic | 9dpa | 50.31751481 | 0 | 25.15875741 | -8.184254996 |
| homeostatic | 9dpa | 0 | 56.19065584 | 28.09532792 | 8.201826527 |
| homeostatic | 9dpa | 161.8185709 | 78.42024534 | 120.1194081 | -1.057548204 |
| homeostatic | 9dpa | 51.32741775 | 0 | 25.66370887 | -8.212226698 |
| homeostatic | 9dpa | 37.03815006 | 14.17564798 | 25.60689902 | -1.421171654 |
| homeostatic | 9dpa | 697.4742224 | 308.2718513 | 502.8730369 | -1.17496129 |
| homeostatic | 9dpa | 215.846903 | 290.01648 | 252.9316915 | 0.425098621 |
| homeostatic | 9dpa | 466.688026 | 369.7235696 | 418.2057978 | -0.336290777 |
| homeostatic | 9dpa | 192.8696297 | 271.1285509 | 231.9990903 | 0.49396444 |
| homeostatic | 9dpa | 0 | 55.6697 | 27.83485 | 8.188048346 |
| homeostatic | 9dpa | 37.00645612 | 65.62695999 | 51.31670806 | 0.832698103 |
| homeostatic | 9dpa | 90.31522155 | 56.52198962 | 73.41860558 | -0.686908109 |
| homeostatic | 9dpa | 865.07884 | 688.3820611 | 776.7304506 | -0.330765756 |
| homeostatic | 9dpa | 87.59318834 | 31.95788237 | 59.77553536 | -1.44086276 |
| homeostatic | 9dpa | 542.6535101 | 661.7421179 | 602.197814 | 0.289348579 |
| homeostatic | 9dpa | 127.129796 | 192.3165364 | 159.7231662 | 0.5967826 |
| homeostatic | 9dpa | 79.84338006 | 157.3824061 | 118.6128931 | 0.979687222 |
| homeostatic | 9dpa | 50.21483021 | 0 | 25.10741511 | -8.180693628 |
| homeostatic | 9dpa | 28.34801044 | 52.19993429 | 40.27397237 | 0.887543578 |
| homeostatic | 9dpa | 134.0243449 | 87.32057513 | 110.67246 | -0.620044093 |
| homeostatic | 9dpa | 0 | 48.62097007 | 24.31048503 | 7.993418613 |
| homeostatic | 9dpa | 274.1859812 | 373.4025064 | 323.7942438 | 0.450963262 |
| homeostatic | 9dpa | 530.9454228 | 365.8800696 | 448.4127462 | -0.539474977 |
| homeostatic | 9dpa | 39.36327011 | 179.7147601 | 109.5390151 | 2.192453153 |
| homeostatic | 9dpa | 1436.941909 | 1613.687999 | 1525.314954 | 0.168250595 |
| homeostatic | 9dpa | 20.69529241 | 61.98106013 | 41.33817627 | 1.586065481 |
| homeostatic | 9dpa | 1244.978827 | 1003.090581 | 1124.034704 | -0.313835664 |
| homeostatic | 9dpa | 587.3912424 | 1012.517916 | 799.9545791 | 0.784398041 |
| homeostatic | 9dpa | 153.5650987 | 66.36780551 | 109.9664521 | -1.216362003 |
| homeostatic | 9dpa | 68.20183385 | 39.98384526 | 54.09283955 | -0.777231184 |

| | | | | | |
|---|---|---|---|---|---|
| homeostatic | 9dpa | 1114.898367 | 645.8618547 | 880.3801106 | -0.788707673 |
| homeostatic | 9dpa | 273.8285627 | 97.0782903 | 185.4534265 | -1.493083471 |
| homeostatic | 9dpa | 0 | 50.07472242 | 25.03736121 | 8.035499453 |
| homeostatic | 9dpa | 0 | 46.83264933 | 23.41632467 | 7.940327268 |
| homeostatic | 9dpa | 407.1267392 | 338.954701 | 373.0407201 | -0.264256986 |
| homeostatic | 9dpa | 1044.533117 | 1183.111964 | 1113.822541 | 0.182407236 |
| homeostatic | 9dpa | 1609.66664 | 2375.488656 | 1992.577648 | 0.562446978 |
| homeostatic | 9dpa | 215.58755 | 279.779841 | 247.6836955 | 0.380596106 |
| homeostatic | 9dpa | 389.2420667 | 561.0558181 | 475.1489424 | 0.52496273 |
| homeostatic | 9dpa | 210.2298073 | 261.5289506 | 235.879379 | 0.320673792 |
| homeostatic | 9dpa | 0 | 53.87848641 | 26.9392432 | 8.140815752 |
| homeostatic | 9dpa | 348.5775729 | 173.5163304 | 261.0469517 | -1.011612881 |
| homeostatic | 9dpa | 0 | 54.64909766 | 27.32454883 | 8.161911018 |
| homeostatic | 9dpa | 891.1138468 | 1157.352813 | 1024.23333 | 0.378160014 |
| homeostatic | 9dpa | 169.6085189 | 102.1868073 | 135.8976631 | -0.72421193 |
| homeostatic | 9dpa | 31.18975434 | 79.91281041 | 55.55128237 | 1.364394592 |
| homeostatic | 9dpa | 2.843318384 | 41.15203384 | 21.99767611 | 3.819637328 |
| homeostatic | 9dpa | 100.4417966 | 211.6175832 | 156.0296899 | 1.072749259 |
| homeostatic | 9dpa | 28.06609584 | 270.5654703 | 149.3157831 | 3.269550356 |
| homeostatic | 9dpa | 21084.13534 | 27574.25349 | 24329.19442 | 0.387254472 |
| homeostatic | 9dpa | 4.09350149 | 29.97210702 | 17.03280426 | 2.867263245 |
| homeostatic | 9dpa | 268.4244665 | 187.4450493 | 227.9347579 | -0.513974632 |
| homeostatic | 9dpa | 46.74333089 | 0 | 23.37166545 | -8.077283232 |
| homeostatic | 9dpa | 45.12637097 | 0 | 22.56318549 | -8.027044142 |
| homeostatic | 9dpa | 694.4864864 | 530.1432598 | 612.3148731 | -0.387458233 |
| homeostatic | 9dpa | 64.27749729 | 37.82337917 | 51.05043823 | -0.781838908 |
| homeostatic | 9dpa | 4.044344094 | 99.70483384 | 51.87458897 | 4.607717049 |
| homeostatic | 9dpa | 202.7045748 | 262.3238384 | 232.5142066 | 0.373281794 |
| homeostatic | 9dpa | 7103.611699 | 8724.069208 | 7913.840454 | 0.296663447 |
| homeostatic | 9dpa | 108.7784545 | 246.0394704 | 177.4089624 | 1.174046515 |
| homeostatic | 9dpa | 157.9724604 | 103.7963732 | 130.8844168 | -0.603291302 |
| homeostatic | 9dpa | 11.41954112 | 65.74619054 | 38.58286583 | 2.530579109 |
| homeostatic | 9dpa | 76.50070607 | 41.03456502 | 58.76763554 | -0.922894989 |
| homeostatic | 9dpa | 88.26350291 | 144.3802908 | 116.3218968 | 0.710563566 |
| homeostatic | 9dpa | 195.9752212 | 147.1779044 | 171.5765628 | -0.411792708 |
| homeostatic | 9dpa | 1106.100726 | 953.0644477 | 1029.582587 | -0.213917801 |
| homeostatic | 9dpa | 2575.220599 | 3094.506905 | 2834.863752 | 0.265943464 |
| homeostatic | 9dpa | 42.67708264 | 20.08918611 | 31.38313438 | -1.068713355 |
| homeostatic | 9dpa | 809.3641788 | 1089.109194 | 949.2366866 | 0.428452618 |
| homeostatic | 9dpa | 95.6283551 | 157.2431972 | 126.4357762 | 0.727693598 |
| homeostatic | 9dpa | 295.4516606 | 10.8533234 | 153.152492 | -4.76012285 |
| homeostatic | 9dpa | 108153.6177 | 133439.1789 | 120796.3983 | 0.303117331 |
| homeostatic | 9dpa | 69.23201359 | 138.6554913 | 103.9437524 | 1.002061135 |
| homeostatic | 9dpa | 59.63551546 | 0 | 29.81775773 | -8.429423428 |
| homeostatic | 9dpa | 61.14271871 | 33.77437411 | 47.45854641 | -0.863989669 |

| | | | | | |
|---|---|---|---|---|---|
| homeostatic | 9dpa | 387.4505097 | 550.5272966 | 468.9889032 | 0.503447478 |
| homeostatic | 9dpa | 271.4700425 | 171.8155467 | 221.6427946 | -0.654765905 |
| homeostatic | 9dpa | 847.1461082 | 707.3632001 | 777.2546541 | -0.258375492 |
| homeostatic | 9dpa | 206.7964294 | 140.0509744 | 173.4237019 | -0.570345888 |
| homeostatic | 9dpa | 189.1163753 | 130.9411009 | 160.0287381 | -0.531252269 |
| homeostatic | 9dpa | 253.1528098 | 140.5949962 | 196.873903 | -0.854502275 |
| homeostatic | 9dpa | 0 | 55.89472582 | 27.94736291 | 8.194510196 |
| homeostatic | 9dpa | 0 | 45.06116063 | 22.53058032 | 7.884598979 |
| homeostatic | 9dpa | 44.41554138 | 0 | 22.20777069 | -8.004136445 |
| homeostatic | 9dpa | 0 | 52.41529739 | 26.20764869 | 8.101907582 |
| homeostatic | 9dpa | 13.09128157 | 46.04969936 | 29.57049046 | 1.815998679 |
| homeostatic | 9dpa | 1274.9385 | 1069.61572 | 1172.27711 | -0.252160612 |
| homeostatic | 9dpa | 7666.065006 | 9261.085089 | 8463.575048 | 0.272831369 |
| homeostatic | 9dpa | 68.14831918 | 136.0983566 | 102.1233379 | 1.001366283 |
| homeostatic | 9dpa | 45.47208427 | 0 | 22.73604214 | -8.037636627 |
| homeostatic | 9dpa | 153.0847707 | 221.7451588 | 187.4149648 | 0.533017283 |
| homeostatic | 9dpa | 177.3689304 | 303.9960288 | 240.6824796 | 0.775354262 |
| homeostatic | 9dpa | 104.8551127 | 57.71973366 | 81.28742319 | -0.85832441 |
| homeostatic | 9dpa | 38.11262827 | 83.11397856 | 60.61330341 | 1.125212794 |
| homeostatic | 9dpa | 712.4654753 | 909.3715062 | 810.9184908 | 0.3556318 |
| homeostatic | 9dpa | 591.7400301 | 1158.81234 | 875.2761852 | 0.969683483 |
| homeostatic | 9dpa | 25.04371983 | 74.25499715 | 49.64935849 | 1.570153044 |
| homeostatic | 9dpa | 45.14115909 | 0 | 22.57057954 | -8.027556692 |
| homeostatic | 9dpa | 6.979759043 | 60.75238202 | 33.86607053 | 3.125069636 |
| homeostatic | 9dpa | 182.5670933 | 55.4096842 | 118.9883887 | -1.712921965 |
| homeostatic | 9dpa | 130.4137477 | 183.6745064 | 157.0441271 | 0.499634468 |
| homeostatic | 9dpa | 343.0385995 | 466.6765896 | 404.8575945 | 0.446356102 |
| homeostatic | 9dpa | 235.9799884 | 151.2434398 | 193.6117141 | -0.645875999 |
| homeostatic | 9dpa | 104.9040311 | 11.38459299 | 58.14431207 | -3.207393658 |
| homeostatic | 9dpa | 74.80518714 | 27.87657652 | 51.34088183 | -1.440340276 |
| homeostatic | 9dpa | 255.1779541 | 172.3986055 | 213.7882798 | -0.561402228 |
| homeostatic | 9dpa | 125.2269761 | 37.61994 | 81.42345803 | -1.73570162 |
| homeostatic | 9dpa | 493.1847404 | 382.6973242 | 437.9410323 | -0.367698134 |
| homeostatic | 9dpa | 2011.281684 | 1688.126106 | 1849.703895 | -0.252607943 |
| homeostatic | 9dpa | 43.69120533 | 0 | 21.84560266 | -7.979972036 |
| homeostatic | 9dpa | 415.7883353 | 542.4892517 | 479.1387935 | 0.387893052 |
| homeostatic | 9dpa | 177.7880413 | 284.328797 | 231.0584192 | 0.681071516 |
| homeostatic | 9dpa | 456.2172457 | 321.769351 | 388.9932983 | -0.505834282 |
| homeostatic | 9dpa | 470.4275443 | 303.6752842 | 387.0514143 | -0.635846605 |
| homeostatic | 9dpa | 71.55033934 | 36.00311965 | 53.77672949 | -0.985847921 |
| homeostatic | 9dpa | 0 | 72.31953922 | 36.15976961 | 8.566717341 |
| homeostatic | 9dpa | 7907.340644 | 8849.986956 | 8378.6638 | 0.162159459 |
| homeostatic | 9dpa | 1001.347762 | 833.7156833 | 917.5317229 | -0.264518647 |
| homeostatic | 9dpa | 0 | 51.0705782 | 25.5352891 | 8.063856438 |
| homeostatic | 9dpa | 0 | 51.05301063 | 25.52650532 | 8.063362056 |

| | | | | | |
|---|---|---|---|---|---|
| homeostatic | 9dpa | 462.0071982 | 540.4286771 | 501.2179376 | 0.224711722 |
| homeostatic | 9dpa | 0 | 48.28596533 | 24.14298267 | 7.983311104 |
| homeostatic | 9dpa | 0 | 48.80846518 | 24.40423259 | 7.998821937 |
| homeostatic | 9dpa | 43.61854456 | 0 | 21.80927228 | -7.978026828 |
| homeostatic | 9dpa | 66.19025299 | 35.29283887 | 50.74154593 | -0.924066241 |
| homeostatic | 9dpa | 49.49969786 | 5.925090617 | 27.71239424 | -3.072955208 |
| homeostatic | 9dpa | 6.73084605 | 57.81994488 | 32.27539547 | 3.089974687 |
| homeostatic | 9dpa | 1390.02482 | 670.9649297 | 1030.494875 | -1.05120231 |
| homeostatic | 9dpa | 0 | 45.8043546 | 22.9021773 | 7.907629566 |
| homeostatic | 9dpa | 352.0295574 | 78.94771852 | 215.4886379 | -2.15291789 |
| homeostatic | 9dpa | 2188.765291 | 2410.576007 | 2299.670649 | 0.139310225 |
| homeostatic | 9dpa | 4784.618125 | 5632.996182 | 5208.807154 | 0.23630906 |
| homeostatic | 9dpa | 474.9685152 | 353.332871 | 414.1506931 | -0.424807347 |
| homeostatic | 9dpa | 45.98572817 | 0 | 22.99286409 | -8.054238289 |
| homeostatic | 9dpa | 126.2404424 | 77.90089008 | 102.0706662 | -0.708272169 |
| homeostatic | 9dpa | 139.6781472 | 192.1861979 | 165.9321726 | 0.459321733 |
| homeostatic | 9dpa | 52.76830864 | 28.94735726 | 40.85783295 | -0.857153801 |
| homeostatic | 9dpa | 188.4319896 | 112.3265318 | 150.3792607 | -0.743959837 |
| homeostatic | 9dpa | 212.3215263 | 151.2790746 | 181.8003004 | -0.491932217 |
| homeostatic | 9dpa | 3910.678309 | 5183.982895 | 4547.330602 | 0.406597467 |
| homeostatic | 9dpa | 1342.907524 | 2199.188126 | 1771.047825 | 0.711320123 |
| homeostatic | 9dpa | 0 | 49.9932034 | 24.9966017 | 8.032800458 |
| homeostatic | 9dpa | 95.86308883 | 41.39394537 | 68.6285171 | -1.220081424 |
| homeostatic | 9dpa | 200.0223809 | 130.944583 | 165.4834819 | -0.61577586 |
| homeostatic | 9dpa | 39.10972103 | 15.15712894 | 27.13342499 | -1.361466736 |
| homeostatic | 9dpa | 153.0219142 | 96.57652514 | 124.7992197 | -0.673375741 |
| homeostatic | 9dpa | 123.4344341 | 349.4902464 | 236.4623402 | 1.504529982 |
| homeostatic | 9dpa | 849.8458608 | 1088.724017 | 969.2849388 | 0.358753247 |
| homeostatic | 9dpa | 289.9171622 | 462.7260643 | 376.3216132 | 0.677068653 |
| homeostatic | 9dpa | 976.8247133 | 707.3164839 | 842.0705986 | -0.466755598 |
| homeostatic | 9dpa | 96.7501895 | 174.7451466 | 135.7476681 | 0.854565948 |
| homeostatic | 9dpa | 0 | 49.38484637 | 24.69242318 | 8.015517902 |
| homeostatic | 9dpa | 4.108142543 | 51.76331276 | 27.93572765 | 3.633878698 |
| homeostatic | 9dpa | 0 | 59.57566533 | 29.78783266 | 8.285747887 |
| homeostatic | 9dpa | 51.10716559 | 3.170071691 | 27.13861864 | -4.008657263 |
| homeostatic | 9dpa | 10096.9008 | 8126.695097 | 9111.797948 | -0.313470862 |
| homeostatic | 9dpa | 18517.16711 | 23592.98716 | 21055.07713 | 0.349629155 |
| homeostatic | 9dpa | 134.310048 | 53.38796658 | 93.84900729 | -1.333692112 |
| homeostatic | 9dpa | 304.7720555 | 396.294916 | 350.5334858 | 0.380162977 |
| homeostatic | 9dpa | 1647.099264 | 1147.665129 | 1397.382196 | -0.522035377 |
| homeostatic | 9dpa | 403.7884645 | 287.9431907 | 345.8658276 | -0.492239506 |
| homeostatic | 9dpa | 0 | 44.67088864 | 22.33544432 | 7.871570595 |
| homeostatic | 9dpa | 9951.526949 | 11641.41014 | 10796.46855 | 0.226445443 |
| homeostatic | 9dpa | 45.28118939 | 0 | 22.64059469 | -8.031575012 |
| homeostatic | 9dpa | 22.64018742 | 78.6350237 | 50.63760556 | 1.798523775 |

| | | | | | |
|---|---|---|---|---|---|
| homeostatic | 9dpa | 203.882392 | 137.4527973 | 170.6675946 | -0.574205465 |
| homeostatic | 9dpa | 204.8287315 | 20.48648444 | 112.657608 | -3.318380211 |
| homeostatic | 9dpa | 932.1828956 | 769.9400317 | 851.0614636 | -0.276296901 |
| homeostatic | 9dpa | 0 | 49.12214751 | 24.56107376 | 8.007484309 |
| homeostatic | 9dpa | 32.66110037 | 11.11011472 | 21.88560755 | -1.515450493 |
| homeostatic | 9dpa | 74.06875667 | 48.41808027 | 61.24341847 | -0.610147187 |
| homeostatic | 9dpa | 80.32539867 | 255.4464364 | 167.8859175 | 1.668149204 |
| homeostatic | 9dpa | 1289.188809 | 1632.25632 | 1460.722564 | 0.341127666 |
| homeostatic | 9dpa | 79.0096135 | 121.784222 | 100.3969177 | 0.619120932 |
| homeostatic | 9dpa | 432.5452448 | 653.342638 | 542.9439414 | 0.594023829 |
| homeostatic | 9dpa | 542.6336781 | 848.7608335 | 695.6972558 | 0.645960152 |
| homeostatic | 9dpa | 533.3545243 | 714.3377586 | 623.8461414 | 0.422011748 |
| homeostatic | 9dpa | 1014.413311 | 1177.00094 | 1095.707126 | 0.215569757 |
| homeostatic | 9dpa | 67.19721236 | 184.7463311 | 125.9717717 | 1.458129657 |
| homeostatic | 9dpa | 690.0506286 | 439.7714781 | 564.9110534 | -0.648311568 |
| homeostatic | 9dpa | 2278.109741 | 3037.105236 | 2657.607489 | 0.415329566 |
| homeostatic | 9dpa | 116.83282 | 186.1375242 | 151.4851721 | 0.666125453 |
| homeostatic | 9dpa | 1705.731143 | 2201.322257 | 1953.5267 | 0.367927559 |
| homeostatic | 9dpa | 39.45048721 | 13.6829284 | 26.5667078 | -1.535801674 |
| homeostatic | 9dpa | 263.1543743 | 346.7829447 | 304.9686595 | 0.404099378 |
| homeostatic | 9dpa | 0 | 46.59814355 | 23.29907177 | 7.932314417 |
| homeostatic | 9dpa | 467.1833173 | 754.9824294 | 611.0828733 | 0.691191614 |
| homeostatic | 9dpa | 130.0651904 | 88.0059607 | 109.0355755 | -0.575224228 |
| homeostatic | 9dpa | 42.98661603 | 0 | 21.49330801 | -7.956572091 |
| homeostatic | 9dpa | 422.8159395 | 283.371397 | 353.0936683 | -0.58038382 |
| homeostatic | 9dpa | 49.21743568 | 28.50571465 | 38.86157516 | -0.791221066 |
| homeostatic | 9dpa | 43.39535831 | 0 | 21.69767916 | -7.970513786 |
| homeostatic | 9dpa | 592.7035914 | 374.8175588 | 483.7605751 | -0.663055203 |
| homeostatic | 9dpa | 268.6114669 | 365.4816468 | 317.0465569 | 0.442227035 |
| homeostatic | 9dpa | 1299.985098 | 871.1202982 | 1085.552698 | -0.577971394 |
| homeostatic | 9dpa | 76.67156911 | 152.4541166 | 114.5628429 | 0.996078479 |
| homeostatic | 9dpa | 143.4045379 | 228.4829715 | 185.9437547 | 0.679086102 |
| homeostatic | 9dpa | 2.503923346 | 68.76199545 | 35.6329594 | 4.799965613 |
| homeostatic | 9dpa | 2.503923346 | 68.76199545 | 35.6329594 | 4.799965613 |
| homeostatic | 9dpa | 2.503923346 | 68.76199545 | 35.6329594 | 4.799965613 |
| homeostatic | 9dpa | 219.7573498 | 303.1988134 | 261.4780816 | 0.468728308 |
| homeostatic | 9dpa | 1678.974602 | 1308.178284 | 1493.576443 | -0.359252711 |
| homeostatic | 9dpa | 2456.759376 | 1928.325108 | 2192.542242 | -0.350001895 |
| homeostatic | 9dpa | 741.8375004 | 605.6110482 | 673.7242743 | -0.296831388 |
| homeostatic | 9dpa | 0 | 51.22317958 | 25.61158979 | 8.068280961 |
| homeostatic | 9dpa | 199.038602 | 250.0138867 | 224.5262443 | 0.334103358 |
| homeostatic | 9dpa | 0 | 45.02958482 | 22.51479241 | 7.882439747 |
| homeostatic | 9dpa | 208.6046721 | 154.3902499 | 181.497461 | -0.447104629 |
| homeostatic | 9dpa | 0 | 46.28695009 | 23.14347505 | 7.923158818 |
| homeostatic | 9dpa | 1587.455552 | 2508.70091 | 2048.078231 | 0.659645191 |

| | | | | | |
|---|---|---|---|---|---|
| homeostatic | 9dpa | 16.88908488 | 50.75171421 | 33.82039954 | 1.582594209 |
| homeostatic | 9dpa | 895.0968598 | 1114.587253 | 1004.842056 | 0.318613589 |
| homeostatic | 9dpa | 867.5387 | 499.8171372 | 683.6779186 | -0.797277777 |
| homeostatic | 9dpa | 94.65555271 | 147.5417182 | 121.0986354 | 0.63692957 |
| homeostatic | 9dpa | 181.2833283 | 238.2165026 | 209.7499155 | 0.396976544 |
| homeostatic | 9dpa | 62.3987027 | 97.05646159 | 79.72758215 | 0.63180227 |
| homeostatic | 9dpa | 838.3095834 | 468.6853812 | 653.4974823 | -0.839051028 |
| homeostatic | 9dpa | 1521.282242 | 893.320953 | 1207.301597 | -0.767884007 |
| homeostatic | 9dpa | 76.24684378 | 47.75047009 | 61.99865693 | -0.688957455 |
| homeostatic | 9dpa | 20.47293979 | 59.22971014 | 39.85132496 | 1.528542565 |
| homeostatic | 9dpa | 21.66995817 | 53.74750538 | 37.70873177 | 1.320247922 |
| homeostatic | 9dpa | 5.186481022 | 178.2811937 | 91.73383734 | 5.085924466 |
| homeostatic | 9dpa | 316.1739872 | 397.7492236 | 356.9616054 | 0.332026468 |
| homeostatic | 9dpa | 102.0185186 | 56.1000422 | 79.05928038 | -0.872322886 |
| homeostatic | 9dpa | 56.45395865 | 90.37990319 | 73.41693092 | 0.67793783 |
| homeostatic | 9dpa | 73.98225958 | 253.0599467 | 163.5211031 | 1.775504612 |
| homeostatic | 9dpa | 196.8858177 | 526.5505711 | 361.7181944 | 1.419508438 |
| homeostatic | 9dpa | 29.32738059 | 10.34993926 | 19.83865992 | -1.493649444 |
| homeostatic | 9dpa | 307.9536438 | 253.1497807 | 280.5517123 | -0.28425152 |
| homeostatic | 9dpa | 41.53060616 | 0 | 20.76530308 | -7.906891813 |
| homeostatic | 9dpa | 2721.353009 | 3288.302111 | 3004.82756 | 0.274075441 |
| homeostatic | 9dpa | 129.888858 | 220.1447386 | 175.0167983 | 0.764964171 |
| homeostatic | 9dpa | 450.3009722 | 162.938544 | 306.6197581 | -1.462714527 |
| homeostatic | 9dpa | 152.6042902 | 98.56618401 | 125.5852371 | -0.626987467 |
| homeostatic | 9dpa | 1780.486388 | 1972.821255 | 1876.653822 | 0.147875753 |
| homeostatic | 9dpa | 188.6681149 | 245.7953173 | 217.2317161 | 0.390642516 |
| homeostatic | 9dpa | 0 | 45.12724638 | 22.56362319 | 7.886059798 |
| homeostatic | 9dpa | 42.12326752 | 0 | 21.06163376 | -7.926929362 |
| homeostatic | 9dpa | 123.0075284 | 83.8253699 | 103.4164492 | -0.560171838 |
| homeostatic | 9dpa | 862.4074839 | 1113.081698 | 987.7445908 | 0.369250323 |
| homeostatic | 9dpa | 201.4967023 | 133.2477124 | 167.3722074 | -0.603086312 |
| homeostatic | 9dpa | 418.1180477 | 318.4819597 | 368.3000037 | -0.391708608 |
| homeostatic | 9dpa | 57.70164151 | 17.4810609 | 37.5913512 | -1.697254941 |
| homeostatic | 9dpa | 41.05448822 | 0 | 20.52724411 | -7.890608554 |
| homeostatic | 9dpa | 717.5157177 | 447.6552429 | 582.5854803 | -0.683475712 |
| homeostatic | 9dpa | 43.43208926 | 0 | 21.71604463 | -7.971047955 |
| homeostatic | 9dpa | 209.4196789 | 157.2802359 | 183.3499574 | -0.423159251 |
| homeostatic | 9dpa | 59.50946232 | 96.32917638 | 77.91931935 | 0.692075414 |
| homeostatic | 9dpa | 47.02071579 | 0 | 23.5103579 | -8.085938578 |
| homeostatic | 9dpa | 15596.99865 | 12012.56544 | 13804.78204 | -0.376834791 |
| homeostatic | 9dpa | 369.7736525 | 460.8749488 | 415.3243007 | 0.319209321 |
| homeostatic | 9dpa | 61.36995127 | 30.56014288 | 45.96504708 | -1.026498458 |
| homeostatic | 9dpa | 0 | 49.00613325 | 24.50306662 | 8.004491406 |
| homeostatic | 9dpa | 0 | 44.69263522 | 22.34631761 | 7.872081051 |
| homeostatic | 9dpa | 95.23898828 | 65.30321878 | 80.27110353 | -0.535956652 |

| | | | | | |
|---|---|---|---|---|---|
| homeostatic | 9dpa | 173.0256791 | 46.84996372 | 109.9378214 | -1.893419641 |
| homeostatic | 9dpa | 230.4692213 | 70.23227539 | 150.3507483 | -1.712137732 |
| homeostatic | 9dpa | 498.8104271 | 698.3204815 | 598.5654543 | 0.486637569 |
| homeostatic | 9dpa | 4242.144151 | 2376.275561 | 3309.209856 | -0.836216198 |
| homeostatic | 9dpa | 272.4518971 | 187.0114755 | 229.7316863 | -0.543367647 |
| homeostatic | 9dpa | 43.27013226 | 114.4326633 | 78.85139777 | 1.402900017 |
| homeostatic | 9dpa | 171.946274 | 99.10437538 | 135.5253247 | -0.795872558 |
| homeostatic | 9dpa | 223.1233737 | 130.580355 | 176.8518643 | -0.776257518 |
| homeostatic | 9dpa | 97.35466427 | 145.0640997 | 121.209382 | 0.584656449 |
| homeostatic | 9dpa | 42.84056403 | 0 | 21.42028201 | -7.951677075 |
| homeostatic | 9dpa | 293.2791894 | 397.6005713 | 345.4398803 | 0.440712143 |
| homeostatic | 9dpa | 105.4082857 | 151.2575041 | 128.3328949 | 0.522266731 |
| homeostatic | 9dpa | 41.53062477 | 0 | 20.76531238 | -7.906839834 |
| homeostatic | 9dpa | 0 | 48.85890246 | 24.42945123 | 7.999466891 |
| homeostatic | 9dpa | 49.92540325 | 81.60323978 | 65.76432151 | 0.701154792 |
| homeostatic | 9dpa | 155.9523857 | 53.47689009 | 104.7146379 | -1.552386862 |
| homeostatic | 9dpa | 997.2805688 | 1314.485842 | 1155.883206 | 0.397516578 |
| homeostatic | 9dpa | 72.51551427 | 46.71619404 | 59.61585415 | -0.651464164 |
| homeostatic | 9dpa | 1663.8831 | 1916.627967 | 1790.255534 | 0.206039451 |
| homeostatic | 9dpa | 59.02353464 | 31.58230755 | 45.3029211 | -0.895311252 |
| homeostatic | 9dpa | 365.7736783 | 298.0902508 | 331.9319645 | -0.291303688 |
| homeostatic | 9dpa | 347.136041 | 216.8871907 | 282.0116158 | -0.679535145 |
| homeostatic | 9dpa | 1367.305776 | 1882.264736 | 1624.785256 | 0.461572879 |
| homeostatic | 9dpa | 176.0365926 | 270.2030945 | 223.1198436 | 0.623298523 |
| homeostatic | 9dpa | 40.36447393 | 0 | 20.18223697 | -7.866143259 |
| homeostatic | 9dpa | 0 | 41.21425872 | 20.60712936 | 7.755500595 |
| homeostatic | 9dpa | 1208.150037 | 1382.948246 | 1295.549142 | 0.194811179 |
| homeostatic | 9dpa | 1429.229389 | 1961.07082 | 1695.150105 | 0.457183743 |
| homeostatic | 9dpa | 0 | 44.59644488 | 22.29822244 | 7.870085754 |
| homeostatic | 9dpa | 39.32939742 | 0 | 19.66469871 | -7.828474309 |
| homeostatic | 9dpa | 1196.134763 | 1445.065572 | 1320.600168 | 0.274033939 |
| homeostatic | 9dpa | 1504.934348 | 1835.265178 | 1670.099763 | 0.2862072 |
| homeostatic | 9dpa | 176.6532557 | 75.7358124 | 126.1945341 | -1.225337149 |
| homeostatic | 9dpa | 309.5018113 | 417.3453735 | 363.4235924 | 0.43198754 |
| homeostatic | 9dpa | 311.0073355 | 437.5376205 | 374.272478 | 0.494631392 |
| homeostatic | 9dpa | 87.20827276 | 166.9475272 | 127.0779 | 0.936952643 |
| homeostatic | 9dpa | 132.5001821 | 243.8997991 | 188.1999906 | 0.879771023 |
| homeostatic | 9dpa | 39.82822359 | 0 | 19.91411179 | -7.846550944 |
| homeostatic | 9dpa | 2.705990098 | 77.53713439 | 40.12156224 | 4.805625341 |
| homeostatic | 9dpa | 306.7748183 | 227.6204778 | 267.197648 | -0.433972598 |
| homeostatic | 9dpa | 133.2171632 | 67.38187583 | 100.2995195 | -0.988949486 |
| homeostatic | 9dpa | 42.04865591 | 16.88292686 | 29.46579138 | -1.335101051 |
| homeostatic | 9dpa | 845.2724246 | 634.5435735 | 739.907999 | -0.41301578 |
| homeostatic | 9dpa | 22.32555679 | 247.5551034 | 134.9403301 | 3.472517865 |
| homeostatic | 9dpa | 42.88386336 | 0 | 21.44193168 | -7.953204806 |

| | | | | | |
|---|---|---|---|---|---|
| homeostatic | 9dpa | 270.3409169 | 194.6185266 | 232.4797218 | -0.468007918 |
| homeostatic | 9dpa | 372.1043097 | 160.8364075 | 266.4703586 | -1.209468367 |
| homeostatic | 9dpa | 232.9498864 | 140.9138188 | 186.9318526 | -0.732401681 |
| homeostatic | 9dpa | 119.1817542 | 33.99344703 | 76.5876006 | -1.808875293 |
| homeostatic | 9dpa | 0 | 43.28354905 | 21.64177453 | 7.825186597 |
| homeostatic | 9dpa | 235.2727769 | 348.8817568 | 292.0772669 | 0.566232716 |
| homeostatic | 9dpa | 38.74648735 | 18.75436689 | 28.75042712 | -1.043384934 |
| homeostatic | 9dpa | 2158.429859 | 2780.682743 | 2469.556301 | 0.365552864 |
| homeostatic | 9dpa | 118.0458719 | 297.4704126 | 207.7581423 | 1.333546535 |
| homeostatic | 9dpa | 66.3843633 | 41.58871804 | 53.98654067 | -0.673041183 |
| homeostatic | 9dpa | 174.3499364 | 313.7619961 | 244.0559663 | 0.846630606 |
| homeostatic | 9dpa | 0 | 41.80060647 | 20.90030324 | 7.775793069 |
| homeostatic | 9dpa | 282.3691229 | 202.3386088 | 242.3538658 | -0.487071971 |
| homeostatic | 9dpa | 125.9914915 | 277.4481394 | 201.7198155 | 1.140273523 |
| homeostatic | 9dpa | 1166.628094 | 981.9780118 | 1074.303053 | -0.250291496 |
| homeostatic | 9dpa | 2611.523459 | 2902.67236 | 2757.09791 | 0.1530512 |
| homeostatic | 9dpa | 1248.76876 | 1547.645975 | 1398.207367 | 0.309522835 |
| homeostatic | 9dpa | 1392.529468 | 897.1326931 | 1144.831081 | -0.635154816 |
| homeostatic | 9dpa | 55.83512059 | 9.751841284 | 32.79348094 | -2.501465822 |
| homeostatic | 9dpa | 10.68699824 | 33.35566912 | 22.02133368 | 1.63836163 |
| homeostatic | 9dpa | 226.2817246 | 122.0924453 | 174.1870849 | -0.89099055 |
| homeostatic | 9dpa | 393.7541459 | 278.8914525 | 336.3227992 | -0.49474552 |
| homeostatic | 9dpa | 0 | 42.67280727 | 21.33640363 | 7.805566374 |
| homeostatic | 9dpa | 456.633206 | 335.6141508 | 396.1236784 | -0.446495285 |
| homeostatic | 9dpa | 80.52026473 | 122.5335254 | 101.526895 | 0.607406655 |
| homeostatic | 9dpa | 479.3673266 | 627.7878093 | 553.577568 | 0.386954659 |
| homeostatic | 9dpa | 45.62624107 | 0 | 22.81312054 | -8.042277556 |
| homeostatic | 9dpa | 166.1797193 | 121.5818392 | 143.8807792 | -0.454505711 |
| homeostatic | 9dpa | 0 | 44.9830699 | 22.49153495 | 7.880384855 |
| homeostatic | 9dpa | 33.98412062 | 14.19046453 | 24.08729257 | -1.271117821 |
| homeostatic | 9dpa | 329.7547332 | 160.9466289 | 245.350681 | -1.036076999 |
| homeostatic | 9dpa | 373.3293701 | 306.6197033 | 339.9745367 | -0.284102579 |
| homeostatic | 9dpa | 227.6236458 | 175.8661534 | 201.7448996 | -0.380900737 |
| homeostatic | 9dpa | 0 | 42.26766076 | 21.13383038 | 7.79120914 |
| homeostatic | 9dpa | 116.1530092 | 61.46972638 | 88.81136781 | -0.927540964 |
| homeostatic | 9dpa | 218.1390142 | 140.5113547 | 179.3251844 | -0.632453651 |
| homeostatic | 9dpa | 921.9565104 | 1136.165065 | 1029.060788 | 0.303993722 |
| homeostatic | 9dpa | 455.972609 | 361.8384875 | 408.9055482 | -0.332433862 |
| homeostatic | 9dpa | 110.2300358 | 64.86987363 | 87.54995472 | -0.771347018 |
| homeostatic | 9dpa | 1395.530961 | 1811.733516 | 1603.632239 | 0.377272759 |
| homeostatic | 9dpa | 33.5039008 | 76.10941252 | 54.80665666 | 1.177987188 |
| homeostatic | 9dpa | 41.17929551 | 0 | 20.58964776 | -7.894262701 |
| homeostatic | 9dpa | 425.8644847 | 528.5284546 | 477.1964697 | 0.316012176 |
| homeostatic | 9dpa | 39.24212781 | 107.8406327 | 73.54138028 | 1.459885379 |
| homeostatic | 9dpa | 99.54488275 | 152.5839765 | 126.0644296 | 0.625212655 |

| | | | | | |
|---|---|---|---|---|---|
| homeostatic | 9dpa | 53.79980612 | 107.7076695 | 80.75373783 | 1.003412803 |
| homeostatic | 9dpa | 1027.616408 | 675.3060246 | 851.4612164 | -0.606468752 |
| homeostatic | 9dpa | 25.48260541 | 82.29362306 | 53.88811423 | 1.703376966 |
| homeostatic | 9dpa | 25.89680163 | 52.00342696 | 38.9501143 | 0.994856501 |
| homeostatic | 9dpa | 38.11700897 | 0 | 19.05850448 | -7.783407705 |
| homeostatic | 9dpa | 3445.525267 | 4266.103795 | 3855.814531 | 0.307832134 |
| homeostatic | 9dpa | 595.6792775 | 774.7759109 | 685.2275942 | 0.382424752 |
| homeostatic | 9dpa | 914.4624516 | 548.8636487 | 731.6630502 | -0.735710101 |
| homeostatic | 9dpa | 1511.623049 | 1315.401574 | 1413.512312 | -0.197714268 |
| homeostatic | 9dpa | 77.30332626 | 140.2912394 | 108.7972828 | 0.849764317 |
| homeostatic | 9dpa | 94.58508583 | 132.7402424 | 113.6626641 | 0.490655399 |
| homeostatic | 9dpa | 2387.813806 | 1600.685064 | 1994.249435 | -0.577551858 |
| homeostatic | 9dpa | 1273.863086 | 1079.983031 | 1176.923058 | -0.236030618 |
| homeostatic | 9dpa | 518.2067966 | 612.1867006 | 565.1967486 | 0.244609799 |
| homeostatic | 9dpa | 136.9314871 | 92.5202145 | 114.7258508 | -0.555159369 |
| homeostatic | 9dpa | 242.4473913 | 321.4480084 | 281.9476999 | 0.407363314 |
| homeostatic | 9dpa | 0 | 41.83080142 | 20.91540071 | 7.775921784 |
| homeostatic | 9dpa | 958.7033368 | 782.4328158 | 870.5680763 | -0.290992743 |
| homeostatic | 9dpa | 1070.581483 | 732.0661992 | 901.3238411 | -0.550647662 |
| homeostatic | 9dpa | 207.4297461 | 94.13241082 | 150.7810784 | -1.144148147 |
| homeostatic | 9dpa | 251.9836439 | 403.7445564 | 327.8641002 | 0.682803143 |
| homeostatic | 9dpa | 3697.258266 | 4579.930761 | 4138.594514 | 0.308691411 |
| homeostatic | 9dpa | 36.7906178 | 469.4318063 | 253.111212 | 3.673481825 |
| homeostatic | 9dpa | 54.23106859 | 146.913435 | 100.5722518 | 1.436728296 |
| homeostatic | 9dpa | 1048.46512 | 1297.485895 | 1172.975508 | 0.30784327 |
| homeostatic | 9dpa | 147.0060522 | 105.3611038 | 126.183578 | -0.48634563 |
| homeostatic | 9dpa | 86.19405641 | 56.99849678 | 71.59627659 | -0.59014924 |
| homeostatic | 9dpa | 67.874626 | 39.84543446 | 53.86003023 | -0.750280365 |
| homeostatic | 9dpa | 0 | 41.5859386 | 20.7929693 | 7.768741406 |
| homeostatic | 9dpa | 2451.109262 | 3204.146197 | 2827.627729 | 0.387133839 |
| homeostatic | 9dpa | 122.2982527 | 62.2397792 | 92.26901597 | -0.967884535 |
| homeostatic | 9dpa | 0 | 40.09016717 | 20.04508359 | 7.715307286 |
| homeostatic | 9dpa | 18454.66956 | 24644.95002 | 21549.80979 | 0.417331817 |
| homeostatic | 9dpa | 43.98619809 | 6.998752234 | 25.49247516 | -2.673923951 |
| homeostatic | 9dpa | 4760.687591 | 6080.530093 | 5420.608842 | 0.353428202 |
| homeostatic | 9dpa | 3484.49668 | 4074.428052 | 3779.462366 | 0.226431727 |
| homeostatic | 9dpa | 1932.742553 | 2310.229348 | 2121.485951 | 0.257857441 |
| homeostatic | 9dpa | 137.7641315 | 331.2844251 | 234.5242783 | 1.2657446 |
| homeostatic | 9dpa | 1633.745335 | 1334.44557 | 1484.095453 | -0.291405788 |
| homeostatic | 9dpa | 59.34845429 | 35.96258927 | 47.65552178 | -0.706836571 |
| homeostatic | 9dpa | 290.0743097 | 383.7788236 | 336.9265666 | 0.405573719 |
| homeostatic | 9dpa | 419.8835781 | 551.6891894 | 485.7863838 | 0.397804003 |
| homeostatic | 9dpa | 1012.712668 | 744.6269053 | 878.6697867 | -0.44559686 |
| homeostatic | 9dpa | 41.80647328 | 0 | 20.90323664 | -7.916240663 |
| homeostatic | 9dpa | 37.11372512 | 80.6619804 | 58.88785276 | 1.11389979 |

| | | | | | |
|---|---|---|---|---|---|
| homeostatic | 9dpa | 118.5297946 | 79.32061973 | 98.92520716 | -0.587245909 |
| homeostatic | 9dpa | 241.1305998 | 576.1161436 | 408.6233717 | 1.258076923 |
| homeostatic | 9dpa | 14.48306381 | 36.70082876 | 25.59194628 | 1.326828872 |
| homeostatic | 9dpa | 280.9875442 | 78.11461682 | 179.5510805 | -1.843491363 |
| homeostatic | 9dpa | 29.87295038 | 52.43947517 | 41.15621278 | 0.808801773 |
| homeostatic | 9dpa | 51.75941148 | 22.09516208 | 36.92728678 | -1.246452928 |
| homeostatic | 9dpa | 335.6709713 | 460.1250203 | 397.8979958 | 0.45996673 |
| homeostatic | 9dpa | 57.43698854 | 183.3196805 | 120.3783345 | 1.677267887 |
| homeostatic | 9dpa | 619.1774194 | 360.2585163 | 489.7179679 | -0.779886555 |
| homeostatic | 9dpa | 293.7485116 | 205.003266 | 249.3758888 | -0.51872363 |
| homeostatic | 9dpa | 68.92893762 | 182.6566219 | 125.7927798 | 1.403571933 |
| homeostatic | 9dpa | 150.8475847 | 92.02895827 | 121.4382715 | -0.710470103 |
| homeostatic | 9dpa | 1037.26349 | 1299.845101 | 1168.554295 | 0.327848928 |
| homeostatic | 9dpa | 481.8904395 | 633.2105283 | 557.5504839 | 0.393950624 |
| homeostatic | 9dpa | 37.72389309 | 0 | 18.86194655 | -7.768593925 |
| homeostatic | 9dpa | 57.39631896 | 85.43387367 | 71.41509632 | 0.570518512 |
| homeostatic | 9dpa | 2221.623503 | 354.7899494 | 1288.206726 | -2.646596405 |
| homeostatic | 9dpa | 189.5629038 | 356.2918663 | 272.9273851 | 0.912572233 |
| homeostatic | 9dpa | 853.3899293 | 1224.439541 | 1038.914735 | 0.522584972 |
| homeostatic | 9dpa | 31879.32308 | 36671.01453 | 34275.1688 | 0.201918624 |
| homeostatic | 9dpa | 120.4203929 | 203.4532265 | 161.9368097 | 0.762786717 |
| homeostatic | 9dpa | 344.3749036 | 430.7351992 | 387.5550514 | 0.324724034 |
| homeostatic | 9dpa | 526.8613169 | 334.08194 | 430.4716284 | -0.658312096 |
| homeostatic | 9dpa | 912.5826556 | 753.991585 | 833.2871203 | -0.279048932 |
| homeostatic | 9dpa | 634.9529095 | 741.1826456 | 688.0677776 | 0.222100563 |
| homeostatic | 9dpa | 925.508863 | 1099.359507 | 1012.434185 | 0.248971877 |
| homeostatic | 9dpa | 41.29062331 | 0 | 20.64531165 | -7.898037642 |
| homeostatic | 9dpa | 78.4021745 | 41.17256701 | 59.78737076 | -0.91730203 |
| homeostatic | 9dpa | 324.9023034 | 253.8831178 | 289.3927106 | -0.363034394 |
| homeostatic | 9dpa | 133.4891191 | 53.22185467 | 93.35548688 | -1.331967035 |
| homeostatic | 9dpa | 47.8248019 | 0 | 23.91240095 | -8.111073707 |
| homeostatic | 9dpa | 166.0322256 | 238.7867483 | 202.4094869 | 0.524986617 |
| homeostatic | 9dpa | 0 | 41.75619415 | 20.87809708 | 7.774796389 |
| homeostatic | 9dpa | 1024.352386 | 1186.370371 | 1105.361379 | 0.213195191 |
| homeostatic | 9dpa | 111.9833441 | 175.5814591 | 143.7824016 | 0.649944866 |
| homeostatic | 9dpa | 1575.115273 | 1106.003178 | 1340.559226 | -0.511495516 |
| homeostatic | 9dpa | 1578.118001 | 1825.140433 | 1701.629217 | 0.210767279 |
| homeostatic | 9dpa | 202.4772186 | 159.3633545 | 180.9202865 | -0.347026775 |
| homeostatic | 9dpa | 801.0291038 | 1085.986751 | 943.5079272 | 0.439166949 |
| homeostatic | 9dpa | 11.08217512 | 31.89010694 | 21.48614103 | 1.536735502 |
| homeostatic | 9dpa | 0 | 45.82513829 | 22.91256915 | 7.907041706 |
| homeostatic | 9dpa | 225.2407818 | 131.4657183 | 178.3532501 | -0.775658576 |
| homeostatic | 9dpa | 814.4828016 | 1704.555703 | 1259.519252 | 1.064723847 |
| homeostatic | 9dpa | 215.0588774 | 317.4094627 | 266.2341701 | 0.565559096 |
| homeostatic | 9dpa | 344.1912832 | 212.7073114 | 278.4492973 | -0.696705174 |

| | | | | | |
|---|---|---|---|---|---|
| homeostatic | 9dpa | 1388.373911 | 1677.638353 | 1533.006132 | 0.273054999 |
| homeostatic | 9dpa | 127.4475975 | 230.7713301 | 179.1094638 | 0.8581241 |
| homeostatic | 9dpa | 38.15079629 | 0 | 19.07539815 | -7.784375677 |
| homeostatic | 9dpa | 29.65816417 | 9.00823798 | 19.33320108 | -1.726477495 |
| homeostatic | 9dpa | 689.8180921 | 573.7673471 | 631.7927196 | -0.266476512 |
| homeostatic | 9dpa | 65.50602533 | 103.6198389 | 84.56293213 | 0.661981871 |
| homeostatic | 9dpa | 1364.602311 | 1616.561367 | 1490.581839 | 0.244788351 |
| homeostatic | 9dpa | 36.52174068 | 0 | 18.26087034 | -7.721631625 |
| homeostatic | 9dpa | 318.0462996 | 197.5464553 | 257.7963774 | -0.690517531 |
| homeostatic | 9dpa | 102.09469 | 56.37920207 | 79.23694604 | -0.858986729 |
| homeostatic | 9dpa | 54.21096982 | 81.58879525 | 67.89988253 | 0.583657625 |
| homeostatic | 9dpa | 201.2984155 | 267.7592866 | 234.5288511 | 0.414251485 |
| homeostatic | 9dpa | 675.914881 | 762.9968515 | 719.4558662 | 0.176872699 |
| homeostatic | 9dpa | 2853.376732 | 3218.914409 | 3036.145571 | 0.172237412 |
| homeostatic | 9dpa | 332.0256647 | 215.4821424 | 273.7539036 | -0.621269025 |
| homeostatic | 9dpa | 127.339843 | 243.0881577 | 185.2140003 | 0.933846115 |
| homeostatic | 9dpa | 86.03791648 | 126.3129199 | 106.1754182 | 0.547780442 |
| homeostatic | 9dpa | 1386.325586 | 1753.043167 | 1569.684377 | 0.340290024 |
| homeostatic | 9dpa | 767.425716 | 503.9936525 | 635.7096842 | -0.606464469 |
| homeostatic | 9dpa | 23.22502238 | 114.0944503 | 68.65973634 | 2.289723885 |
| homeostatic | 9dpa | 184.1135963 | 239.1658857 | 211.639741 | 0.383807208 |
| homeostatic | 9dpa | 16.83213718 | 46.5710794 | 31.70160829 | 1.456707178 |
| homeostatic | 9dpa | 128.0093819 | 254.8578615 | 191.4336217 | 0.992043591 |
| homeostatic | 9dpa | 1270.54318 | 1068.570043 | 1169.556612 | -0.250863912 |
| homeostatic | 9dpa | 366.2000608 | 294.4453649 | 330.3227128 | -0.31584257 |
| homeostatic | 9dpa | 199.6980882 | 266.6851786 | 233.1916334 | 0.416960981 |
| homeostatic | 9dpa | 91.93933705 | 63.80434779 | 77.87184242 | -0.531325317 |
| homeostatic | 9dpa | 53.16236124 | 86.26933837 | 69.7158498 | 0.690170143 |
| homeostatic | 9dpa | 107.1494808 | 176.8226905 | 141.9860856 | 0.717308414 |
| homeostatic | 9dpa | 418.4262789 | 301.6650152 | 360.0456471 | -0.471402254 |
| homeostatic | 9dpa | 356.1930472 | 245.8435242 | 301.0182857 | -0.541287484 |
| homeostatic | 9dpa | 108.4875645 | 223.0743758 | 165.7809702 | 1.039826431 |
| homeostatic | 9dpa | 91.01194388 | 134.233331 | 112.6226374 | 0.55337041 |
| homeostatic | 9dpa | 0 | 41.3898133 | 20.69490665 | 7.761893883 |
| homeostatic | 9dpa | 1360.544164 | 1713.184476 | 1536.86432 | 0.333629049 |
| homeostatic | 9dpa | 38.65005736 | 18.98429959 | 28.81717847 | -1.019964062 |
| homeostatic | 9dpa | 70.81758126 | 253.2730715 | 162.0453264 | 1.839075335 |
| homeostatic | 9dpa | 163.5127217 | 114.9761614 | 139.2444416 | -0.514393484 |
| homeostatic | 9dpa | 2048.818174 | 1457.108954 | 1752.963564 | -0.490566458 |
| homeostatic | 9dpa | 529.9849305 | 740.7160209 | 635.3504757 | 0.484470371 |
| homeostatic | 9dpa | 9.295911106 | 198.3612009 | 103.828556 | 4.412631691 |
| homeostatic | 9dpa | 0 | 42.99354371 | 21.49677186 | 7.815261178 |
| homeostatic | 9dpa | 75.49548685 | 49.37142755 | 62.4334572 | -0.613447153 |
| homeostatic | 9dpa | 3.119323135 | 34.89547959 | 19.00740136 | 3.482104938 |
| homeostatic | 9dpa | 350.6473449 | 436.1983477 | 393.4228463 | 0.317165411 |

| | | | | | |
|---|---|---|---|---|---|
| homeostatic | 9dpa | 169.8388223 | 247.2984986 | 208.5686604 | 0.537746183 |
| homeostatic | 9dpa | 28.48451758 | 67.84619365 | 48.16535561 | 1.258425361 |
| homeostatic | 9dpa | 0 | 42.03473064 | 21.01736532 | 7.782619426 |
| homeostatic | 9dpa | 397.0406126 | 323.0932829 | 360.0669478 | -0.299850744 |
| homeostatic | 9dpa | 13.85367845 | 45.26432456 | 29.5590015 | 1.708821406 |
| homeostatic | 9dpa | 0 | 41.27158743 | 20.63579371 | 7.757089094 |
| homeostatic | 9dpa | 0 | 39.4589093 | 19.72945465 | 7.692171397 |
| homeostatic | 9dpa | 152.2357545 | 105.7188881 | 128.9773213 | -0.533556154 |
| homeostatic | 9dpa | 139.8835586 | 199.736329 | 169.8099438 | 0.521111348 |
| homeostatic | 9dpa | 4777.557055 | 5827.335648 | 5302.446352 | 0.287113012 |
| homeostatic | 9dpa | 182.0026647 | 134.2588226 | 158.1307436 | -0.438941866 |
| homeostatic | 9dpa | 0 | 46.30486453 | 23.15243227 | 7.922794851 |
| homeostatic | 9dpa | 1410.130718 | 998.1953638 | 1204.163041 | -0.498628061 |
| homeostatic | 9dpa | 57.74025119 | 35.61308983 | 46.67667051 | -0.701899934 |
| homeostatic | 9dpa | 100.3337623 | 55.67633083 | 78.00504656 | -0.848373616 |
| homeostatic | 9dpa | 708.4302113 | 418.5059485 | 563.4680799 | -0.761508186 |
| homeostatic | 9dpa | 4.960981847 | 1677.62067 | 841.2908261 | 8.395203266 |
| homeostatic | 9dpa | 86.81908538 | 131.0824439 | 108.9507647 | 0.592375989 |
| homeostatic | 9dpa | 0 | 42.62944641 | 21.3147232 | 7.802741772 |
| homeostatic | 9dpa | 308.7994544 | 498.2030096 | 403.501232 | 0.693222182 |
| homeostatic | 9dpa | 43.61624413 | 0 | 21.80812206 | -7.977114426 |
| homeostatic | 9dpa | 209.0479355 | 140.5441014 | 174.7960185 | -0.579893053 |
| homeostatic | 9dpa | 60.4535884 | 6.365189392 | 33.4093889 | -3.271865102 |
| homeostatic | 9dpa | 69517.48342 | 81140.18576 | 75328.83459 | 0.223087083 |
| homeostatic | 9dpa | 3741.334873 | 4517.75804 | 4129.546456 | 0.272424939 |
| homeostatic | 9dpa | 519.1237798 | 380.4189254 | 449.7713526 | -0.448124856 |
| homeostatic | 9dpa | 637.3858721 | 194.2380015 | 415.8119368 | -1.713441911 |
| homeostatic | 9dpa | 134.697907 | 72.65097835 | 103.6744427 | -0.901850468 |
| homeostatic | 9dpa | 67.80886592 | 44.25989126 | 56.03437859 | -0.630470579 |
| homeostatic | 9dpa | 1530.494289 | 946.5853835 | 1238.539836 | -0.693106556 |
| homeostatic | 9dpa | 269.7054768 | 383.4565123 | 326.5809946 | 0.507789543 |
| homeostatic | 9dpa | 749.5244818 | 1175.048623 | 962.2865525 | 0.648899856 |
| homeostatic | 9dpa | 39.77502866 | 0 | 19.88751433 | -7.844164381 |
| homeostatic | 9dpa | 0 | 41.00682036 | 20.50341018 | 7.747040469 |
| homeostatic | 9dpa | 41.90802346 | 0 | 20.95401173 | -7.919513021 |
| homeostatic | 9dpa | 23.45865503 | 74.4315558 | 48.94510541 | 1.672166201 |
| homeostatic | 9dpa | 55.76721414 | 18.98671253 | 37.37696333 | -1.552333661 |
| homeostatic | 9dpa | 23.6628701 | 67.86017537 | 45.76152273 | 1.512292924 |
| homeostatic | 9dpa | 692.1220984 | 783.5289882 | 737.8255433 | 0.180130687 |
| homeostatic | 9dpa | 720.1593992 | 542.6991753 | 631.4292872 | -0.408304582 |
| homeostatic | 9dpa | 35.88377254 | 0 | 17.94188627 | -7.696423378 |
| homeostatic | 9dpa | 2449.623237 | 2065.022366 | 2257.322801 | -0.24653222 |
| homeostatic | 9dpa | 680.9388071 | 793.2350436 | 737.0869254 | 0.221259504 |
| homeostatic | 9dpa | 732.3297475 | 941.3980358 | 836.8638917 | 0.362529781 |
| homeostatic | 9dpa | 87.02782056 | 59.69327755 | 73.36054905 | -0.548714992 |

| | | | | | |
|---|---|---|---|---|---|
| homeostatic | 9dpa | 35.89405674 | 0 | 17.94702837 | -7.696453738 |
| homeostatic | 9dpa | 237.3777248 | 302.2196452 | 269.798685 | 0.356773563 |
| homeostatic | 9dpa | 40.94866237 | 19.25313692 | 30.10089964 | -1.114410459 |
| homeostatic | 9dpa | 2318.096521 | 3048.325578 | 2683.21105 | 0.395579775 |
| homeostatic | 9dpa | 54.35807347 | 96.32009102 | 75.33908224 | 0.813274039 |
| homeostatic | 9dpa | 633.5249393 | 481.6096902 | 557.5673148 | -0.397527673 |
| homeostatic | 9dpa | 19.78703786 | 50.14747129 | 34.96725457 | 1.33853526 |
| homeostatic | 9dpa | 35.40741776 | 0 | 17.70370888 | -7.676817599 |
| homeostatic | 9dpa | 470.7980931 | 366.1677469 | 418.48292 | -0.361761296 |
| homeostatic | 9dpa | 36.08040213 | 0 | 18.04020106 | -7.704018586 |
| homeostatic | 9dpa | 48.80779766 | 126.4161786 | 87.61198811 | 1.37524463 |
| homeostatic | 9dpa | 190.2342166 | 125.1676437 | 157.7009302 | -0.606723644 |
| homeostatic | 9dpa | 99.30400497 | 66.62579818 | 82.96490157 | -0.572143102 |
| homeostatic | 9dpa | 232.3348123 | 309.2840565 | 270.8094344 | 0.405626695 |
| homeostatic | 9dpa | 5.356811803 | 33.93695348 | 19.64688264 | 2.641854996 |
| homeostatic | 9dpa | 3.623504817 | 51.75332036 | 27.68841259 | 3.836807938 |
| homeostatic | 9dpa | 229.5771967 | 279.6273778 | 254.6022872 | 0.287900442 |
| homeostatic | 9dpa | 459.792887 | 105.5535065 | 282.6731967 | -2.12555116 |
| homeostatic | 9dpa | 190.7471535 | 278.4923854 | 234.6197694 | 0.54875285 |
| homeostatic | 9dpa | 330.969063 | 180.4617788 | 255.7154209 | -0.872273887 |
| homeostatic | 9dpa | 40.43946552 | 14.28493873 | 27.36220212 | -1.512670839 |
| homeostatic | 9dpa | 164.6793684 | 96.26654182 | 130.4729551 | -0.774788614 |
| homeostatic | 9dpa | 174.4801822 | 230.1024223 | 202.2913022 | 0.40131438 |
| homeostatic | 9dpa | 505.8608381 | 1025.32694 | 765.593889 | 1.019339303 |
| homeostatic | 9dpa | 150.514248 | 113.4613826 | 131.9878153 | -0.403998981 |
| homeostatic | 9dpa | 0 | 42.11574909 | 21.05787454 | 7.785483112 |
| homeostatic | 9dpa | 51.61496216 | 149.1320029 | 100.3734825 | 1.534109004 |
| homeostatic | 9dpa | 54.35917568 | 11.66084822 | 33.01001195 | -2.239414605 |
| homeostatic | 9dpa | 53.02605745 | 103.7124189 | 78.36923819 | 0.966350913 |
| homeostatic | 9dpa | 99.70163419 | 172.4675453 | 136.0845897 | 0.794956255 |
| homeostatic | 9dpa | 178.8278932 | 77.64575804 | 128.2368256 | -1.207188578 |
| homeostatic | 9dpa | 136.5149635 | 92.43316527 | 114.4740644 | -0.573589826 |
| homeostatic | 9dpa | 121.2471669 | 171.2425825 | 146.2448747 | 0.497643505 |
| homeostatic | 9dpa | 489.2183067 | 795.0329765 | 642.1256416 | 0.701183276 |
| homeostatic | 9dpa | 1222.821079 | 900.7135691 | 1061.767324 | -0.441243539 |
| homeostatic | 9dpa | 0 | 39.8975292 | 19.9487646 | 7.707297249 |
| homeostatic | 9dpa | 36.81786846 | 0 | 18.40893423 | -7.732797316 |
| homeostatic | 9dpa | 625.5157576 | 830.559389 | 728.0375733 | 0.406634734 |
| homeostatic | 9dpa | 109.9658965 | 72.26230973 | 91.11410312 | -0.612490013 |
| homeostatic | 9dpa | 2444.539967 | 1889.498817 | 2167.019392 | -0.372417255 |
| homeostatic | 9dpa | 7866.373099 | 9320.402989 | 8593.388044 | 0.244937033 |
| homeostatic | 9dpa | 207.5384979 | 157.3951947 | 182.4668463 | -0.410057461 |
| homeostatic | 9dpa | 272.7770882 | 113.0139999 | 192.8955441 | -1.276149114 |
| homeostatic | 9dpa | 226.0392613 | 158.0134064 | 192.0263339 | -0.517343049 |
| homeostatic | 9dpa | 82.27622261 | 51.72541402 | 67.00081831 | -0.687829791 |

| | | | | | |
|---|---|---|---|---|---|
| homeostatic | 9dpa | 159.0994899 | 249.7148529 | 204.4071714 | 0.646179315 |
| homeostatic | 9dpa | 36.97682078 | 0 | 18.48841039 | -7.739362937 |
| homeostatic | 9dpa | 305.5208976 | 223.8188539 | 264.6698757 | -0.448755452 |
| homeostatic | 9dpa | 160.5078376 | 108.8696369 | 134.6887373 | -0.555122077 |
| homeostatic | 9dpa | 96.28277032 | 42.07858305 | 69.18067669 | -1.208281286 |
| homeostatic | 9dpa | 207.2046866 | 154.0605444 | 180.6326155 | -0.43343754 |
| homeostatic | 9dpa | 87.05694418 | 25.57829641 | 56.31762029 | -1.760943918 |
| homeostatic | 9dpa | 31.01494743 | 88.68886586 | 59.85190664 | 1.516601246 |
| homeostatic | 9dpa | 25.21924046 | 52.38045466 | 38.79984756 | 1.035875475 |
| homeostatic | 9dpa | 0 | 37.13153151 | 18.56576576 | 7.604318931 |
| homeostatic | 9dpa | 41.18397652 | 16.46999336 | 28.82698494 | -1.299017552 |
| homeostatic | 9dpa | 0 | 36.61541079 | 18.30770539 | 7.584559247 |
| homeostatic | 9dpa | 76.11037386 | 46.83424878 | 61.47231132 | -0.709396863 |
| homeostatic | 9dpa | 0 | 37.26976651 | 18.63488326 | 7.61027393 |
| homeostatic | 9dpa | 175.4761331 | 107.2979085 | 141.3870208 | -0.708292126 |
| homeostatic | 9dpa | 320.3248292 | 257.3910781 | 288.8579536 | -0.313333585 |
| homeostatic | 9dpa | 273.4526277 | 143.9087329 | 208.6806803 | -0.931687352 |
| homeostatic | 9dpa | 37.92009391 | 0 | 18.96004695 | -7.775425006 |
| homeostatic | 9dpa | 10148.37585 | 8061.828538 | 9105.102194 | -0.332247374 |
| homeostatic | 9dpa | 2150.767385 | 1324.00138 | 1737.384382 | -0.69944404 |
| homeostatic | 9dpa | 35.41861378 | 0 | 17.70930689 | -7.677242241 |
| homeostatic | 9dpa | 567.2273229 | 172.3182275 | 369.7727752 | -1.720032526 |
| homeostatic | 9dpa | 421.0101086 | 144.4871925 | 282.7486506 | -1.546478318 |
| homeostatic | 9dpa | 160.9283899 | 212.0775966 | 186.5029933 | 0.408606393 |
| homeostatic | 9dpa | 395.2977875 | 209.7356005 | 302.516694 | -0.916254775 |
| homeostatic | 9dpa | 333.7316929 | 437.1539727 | 385.4428328 | 0.393776703 |
| homeostatic | 9dpa | 161.6778713 | 111.2376686 | 136.4577699 | -0.553039981 |
| homeostatic | 9dpa | 48.2262841 | 18.03337572 | 33.12982991 | -1.419923566 |
| homeostatic | 9dpa | 45.99975483 | 6.83895995 | 26.41935739 | -2.714950494 |
| homeostatic | 9dpa | 58.55258611 | 30.99364137 | 44.77311374 | -0.903806252 |
| homeostatic | 9dpa | 1757.199076 | 1491.831577 | 1624.515327 | -0.236105749 |
| homeostatic | 9dpa | 2.011334007 | 50.13884993 | 26.07509197 | 4.62959923 |
| homeostatic | 9dpa | 1363.80909 | 969.361755 | 1166.585423 | -0.493373779 |
| homeostatic | 9dpa | 3.743535309 | 45.43549916 | 24.58951723 | 3.607118772 |
| homeostatic | 9dpa | 531.5385198 | 392.380266 | 461.9593929 | -0.438376546 |
| homeostatic | 9dpa | 18577.80518 | 23309.46747 | 20943.63632 | 0.327371747 |
| homeostatic | 9dpa | 563.5548871 | 679.0038774 | 621.2793822 | 0.268619563 |
| homeostatic | 9dpa | 247.776716 | 103.1776052 | 175.4771606 | -1.265989624 |
| homeostatic | 9dpa | 0 | 39.10793098 | 19.55396549 | 7.678388485 |
| homeostatic | 9dpa | 1779.903007 | 1363.026346 | 1571.464676 | -0.384544564 |
| homeostatic | 9dpa | 35.4724808 | 0 | 17.7362404 | -7.679313847 |
| homeostatic | 9dpa | 0 | 37.95197837 | 18.97598919 | 7.635465528 |
| homeostatic | 9dpa | 10.0277613 | 70.86239608 | 40.44507869 | 2.813445792 |
| homeostatic | 9dpa | 270.6251353 | 118.1372055 | 194.3811704 | -1.202846864 |
| homeostatic | 9dpa | 33.07692689 | 68.59395336 | 50.83544013 | 1.0434501 |

| | | | | | |
|---|---|---|---|---|---|
| homeostatic | 9dpa | 1216.116919 | 1578.784619 | 1397.450769 | 0.377977284 |
| homeostatic | 9dpa | 1423.020188 | 1034.630477 | 1228.825332 | -0.460508422 |
| homeostatic | 9dpa | 3148.493629 | 4535.745102 | 3842.119366 | 0.526404592 |
| homeostatic | 9dpa | 546.9690266 | 460.4027013 | 503.6858639 | -0.249222212 |
| homeostatic | 9dpa | 515.6536387 | 368.4252602 | 442.0394495 | -0.488356058 |
| homeostatic | 9dpa | 113868.5787 | 64056.85581 | 88962.71725 | -0.82994676 |
| homeostatic | 9dpa | 487.9946607 | 627.5369964 | 557.7658285 | 0.364758725 |
| homeostatic | 9dpa | 3.849433172 | 33.54732922 | 18.6983812 | 3.144432378 |
| homeostatic | 9dpa | 183.7166631 | 139.1089408 | 161.4128019 | -0.410121491 |
| homeostatic | 9dpa | 273.4830214 | 183.7016926 | 228.592357 | -0.573901473 |
| homeostatic | 9dpa | 110.7833548 | 196.8689829 | 153.8261688 | 0.832171141 |
| homeostatic | 9dpa | 73.34645884 | 34.11172612 | 53.72909248 | -1.109857008 |
| homeostatic | 9dpa | 242.1378741 | 184.7112975 | 213.4245858 | -0.396157525 |
| homeostatic | 9dpa | 189.1347228 | 102.3233759 | 145.7290494 | -0.889483788 |
| homeostatic | 9dpa | 0 | 34.66573881 | 17.3328694 | 7.506367251 |
| homeostatic | 9dpa | 325.7901714 | 408.642229 | 367.2162002 | 0.323845824 |
| homeostatic | 9dpa | 267.8197897 | 208.9792012 | 238.3994954 | -0.36424965 |
| homeostatic | 9dpa | 7.283511037 | 34.95077597 | 21.1171435 | 2.265632284 |
| homeostatic | 9dpa | 0 | 40.81645175 | 20.40822587 | 7.740535935 |
| homeostatic | 9dpa | 0 | 38.63804263 | 19.31902132 | 7.66155588 |
| homeostatic | 9dpa | 42.18429043 | 83.39787644 | 62.79108343 | 0.979165122 |
| homeostatic | 9dpa | 283.4002154 | 186.3590361 | 234.8796258 | -0.607012308 |
| homeostatic | 9dpa | 98.08027909 | 222.9450099 | 160.5126445 | 1.188506154 |
| homeostatic | 9dpa | 986.3168676 | 615.3909715 | 800.8539196 | -0.680571871 |
| homeostatic | 9dpa | 770.7935775 | 994.6382365 | 882.715907 | 0.367881748 |
| homeostatic | 9dpa | 36.33394927 | 13.07936375 | 24.70665651 | -1.483539724 |
| homeostatic | 9dpa | 90.49691958 | 311.335815 | 200.9163673 | 1.78279103 |
| homeostatic | 9dpa | 405.7548163 | 320.2901574 | 363.0224869 | -0.33785639 |
| homeostatic | 9dpa | 3743.130866 | 4681.381178 | 4212.256022 | 0.322080063 |
| homeostatic | 9dpa | 22.93719657 | 52.16903517 | 37.55311587 | 1.181177388 |
| homeostatic | 9dpa | 149.2419583 | 304.8231466 | 227.0325524 | 1.027415141 |
| homeostatic | 9dpa | 0 | 35.19057333 | 17.59528667 | 7.527522828 |
| homeostatic | 9dpa | 250.2860819 | 100.0676036 | 175.1768427 | -1.323040565 |
| homeostatic | 9dpa | 4737.444341 | 6060.227233 | 5398.835787 | 0.355699045 |
| homeostatic | 9dpa | 25.94781563 | 64.11680671 | 45.03231117 | 1.302540459 |
| homeostatic | 9dpa | 1497.798265 | 1247.405724 | 1372.601995 | -0.263755919 |
| homeostatic | 9dpa | 57.62535184 | 103.7672611 | 80.69630649 | 0.848310879 |
| homeostatic | 9dpa | 61.94410413 | 153.4939933 | 107.7190487 | 1.312747598 |
| homeostatic | 9dpa | 681.3914527 | 834.3691401 | 757.8802964 | 0.290106484 |
| homeostatic | 9dpa | 368.3398696 | 447.3671898 | 407.8535297 | 0.275414169 |
| homeostatic | 9dpa | 851.4233896 | 1030.679918 | 941.0516535 | 0.274207081 |
| homeostatic | 9dpa | 74.90627842 | 47.14564338 | 61.0259609 | -0.65566233 |
| homeostatic | 9dpa | 4880.945081 | 4221.907813 | 4551.426447 | -0.208880916 |
| homeostatic | 9dpa | 44.52272525 | 70.75031541 | 57.63652033 | 0.663158126 |
| homeostatic | 9dpa | 295.5825137 | 371.3544933 | 333.4685035 | 0.333537775 |

| | | | | | |
|---|---|---|---|---|---|
| homeostatic | 9dpa | 486.4512437 | 385.0574676 | 435.7543557 | -0.331865772 |
| homeostatic | 9dpa | 2015.494938 | 1224.88796 | 1620.191449 | -0.71862776 |
| homeostatic | 9dpa | 579.3266349 | 398.2114201 | 488.7690275 | -0.543805771 |
| homeostatic | 9dpa | 176.1671493 | 249.2030955 | 212.6851224 | 0.501008264 |
| homeostatic | 9dpa | 0 | 39.08371476 | 19.54185738 | 7.677865498 |
| homeostatic | 9dpa | 112.107708 | 78.72965999 | 95.41868402 | -0.523879434 |
| homeostatic | 9dpa | 287.7130256 | 171.1112054 | 229.4121155 | -0.748633917 |
| homeostatic | 9dpa | 68.07542817 | 17.66988086 | 42.87265451 | -1.957462614 |
| homeostatic | 9dpa | 552.9415581 | 412.7222303 | 482.8318942 | -0.420349106 |
| homeostatic | 9dpa | 362.9310712 | 438.1402415 | 400.5356564 | 0.274976368 |
| homeostatic | 9dpa | 935.9624455 | 1312.089167 | 1124.025806 | 0.488739882 |
| homeostatic | 9dpa | 355.2697885 | 266.3953834 | 310.832586 | -0.422497196 |
| homeostatic | 9dpa | 22.77541666 | 3155.998418 | 1589.386917 | 7.112587773 |
| homeostatic | 9dpa | 1002.310794 | 853.0732519 | 927.692023 | -0.236834017 |
| homeostatic | 9dpa | 5202.891898 | 6023.471448 | 5613.181673 | 0.211432877 |
| homeostatic | 9dpa | 70.5836863 | 21.3585714 | 45.97112885 | -1.719496053 |
| homeostatic | 9dpa | 49.55455677 | 19.99523033 | 34.77489355 | -1.299026386 |
| homeostatic | 9dpa | 0 | 36.86781418 | 18.43390709 | 7.593541665 |
| homeostatic | 9dpa | 112.823156 | 69.47804925 | 91.15060263 | -0.690775138 |
| homeostatic | 9dpa | 48.2123445 | 14.12882145 | 31.17058297 | -1.78260286 |
| homeostatic | 9dpa | 33.88403789 | 0 | 16.94201895 | -7.613063606 |
| homeostatic | 9dpa | 127.7704881 | 167.2879576 | 147.5292228 | 0.391450995 |
| homeostatic | 9dpa | 2024.160717 | 2477.408586 | 2250.784652 | 0.291934662 |
| homeostatic | 9dpa | 256.9699728 | 184.4786687 | 220.7243207 | -0.483966103 |
| homeostatic | 9dpa | 62.46935867 | 29.70219591 | 46.08577729 | -1.089537252 |
| homeostatic | 9dpa | 105.8874232 | 77.19741852 | 91.54242087 | -0.460970144 |
| homeostatic | 9dpa | 1318.629561 | 1075.42968 | 1197.02962 | -0.292684504 |
| homeostatic | 9dpa | 188.1441152 | 265.7792937 | 226.9617045 | 0.50129371 |
| homeostatic | 9dpa | 521.374655 | 416.6828524 | 469.0287537 | -0.323971926 |
| homeostatic | 9dpa | 26.62705108 | 179.5302754 | 103.0786633 | 2.753599076 |
| homeostatic | 9dpa | 49.58048703 | 29.11574137 | 39.3481142 | -0.751769414 |
| homeostatic | 9dpa | 130.3229201 | 89.29738269 | 109.8101514 | -0.555873423 |
| homeostatic | 9dpa | 70.2425922 | 142.7729555 | 106.5077739 | 1.0296214 |
| homeostatic | 9dpa | 2038.303983 | 1765.616227 | 1901.960105 | -0.205542037 |
| homeostatic | 9dpa | 567.1726143 | 857.0786585 | 712.1256364 | 0.597356386 |
| homeostatic | 9dpa | 724.4864791 | 830.4704722 | 777.4784757 | 0.198279545 |
| homeostatic | 9dpa | 87.54839964 | 55.35953082 | 71.45396523 | -0.643403112 |
| homeostatic | 9dpa | 102.0715408 | 460.725983 | 281.3987619 | 2.174900838 |
| homeostatic | 9dpa | 0 | 36.44744155 | 18.22372077 | 7.577105546 |
| homeostatic | 9dpa | 266.3194271 | 379.836776 | 323.0781016 | 0.515523802 |
| homeostatic | 9dpa | 93.47288844 | 45.76528671 | 69.61908757 | -1.035607206 |
| homeostatic | 9dpa | 1311.71875 | 1604.172859 | 1457.945804 | 0.290727388 |
| homeostatic | 9dpa | 238.5086866 | 342.4477397 | 290.4782132 | 0.523561429 |
| homeostatic | 9dpa | 251.9533264 | 357.0457384 | 304.4995324 | 0.496742438 |
| homeostatic | 9dpa | 247.6955218 | 325.6174387 | 286.6564803 | 0.401121833 |

| | | | | | |
|---|---|---|---|---|---|
| homeostatic | 9dpa | 134.4014477 | 68.82581223 | 101.61363 | -0.952449069 |
| homeostatic | 9dpa | 211.6856929 | 363.8848822 | 287.7852876 | 0.783684279 |
| homeostatic | 9dpa | 1358.724557 | 1640.440885 | 1499.582721 | 0.271571513 |
| homeostatic | 9dpa | 362.2582891 | 182.5968705 | 272.4275798 | -0.990067101 |
| homeostatic | 9dpa | 7430.168762 | 9615.778471 | 8522.973617 | 0.372224546 |
| homeostatic | 9dpa | 426.2871126 | 587.3981846 | 506.8426486 | 0.462203975 |
| homeostatic | 9dpa | 135.8211612 | 308.346116 | 222.0836386 | 1.183781529 |
| homeostatic | 9dpa | 1130.801291 | 1333.651775 | 1232.226533 | 0.239372633 |
| homeostatic | 9dpa | 666.3151789 | 567.4315102 | 616.8733445 | -0.232121696 |
| homeostatic | 9dpa | 474.9690272 | 374.1574915 | 424.5632593 | -0.340165537 |
| homeostatic | 9dpa | 3074.118901 | 3658.171622 | 3366.145262 | 0.251907118 |
| homeostatic | 9dpa | 445.1367149 | 370.9620173 | 408.0493661 | -0.270084917 |
| homeostatic | 9dpa | 10095.05864 | 11657.00986 | 10876.03425 | 0.207657463 |
| homeostatic | 9dpa | 305.0284052 | 231.5568934 | 268.2926493 | -0.39946421 |
| homeostatic | 9dpa | 19.38975422 | 60.90995517 | 40.1498547 | 1.663136591 |
| homeostatic | 9dpa | 480.20381 | 612.3837964 | 546.2938032 | 0.352900072 |
| homeostatic | 9dpa | 194.441942 | 139.9118493 | 167.1768956 | -0.482018107 |
| homeostatic | 9dpa | 24.13511534 | 97.03939879 | 60.58725707 | 2.004439303 |
| homeostatic | 9dpa | 89.08743258 | 153.9114932 | 121.4994629 | 0.780179546 |
| homeostatic | 9dpa | 74.97547394 | 32.37323092 | 53.67435243 | -1.199416367 |
| homeostatic | 9dpa | 42.33819603 | 110.3145938 | 76.32639493 | 1.376230199 |
| homeostatic | 9dpa | 104.8318216 | 72.10783914 | 88.46983039 | -0.547852735 |
| homeostatic | 9dpa | 0 | 36.57115958 | 18.28557979 | 7.583642784 |
| homeostatic | 9dpa | 44.07665518 | 74.51452689 | 59.29559103 | 0.763215647 |
| homeostatic | 9dpa | 91.03943285 | 54.24572486 | 72.64257886 | -0.748002865 |
| homeostatic | 9dpa | 18511.64347 | 21962.57119 | 20237.10733 | 0.246702185 |
| homeostatic | 9dpa | 1748.710446 | 2410.32881 | 2079.519628 | 0.462788933 |
| homeostatic | 9dpa | 0 | 33.97761623 | 16.98880812 | 7.47704774 |
| homeostatic | 9dpa | 30.70755188 | 52.22810546 | 41.46782867 | 0.769757771 |
| homeostatic | 9dpa | 0 | 34.58984161 | 17.2949208 | 7.502518001 |
| homeostatic | 9dpa | 33.2409197 | 0 | 16.62045985 | -7.585626022 |
| homeostatic | 9dpa | 388.7954577 | 658.1387526 | 523.4671052 | 0.760365382 |
| homeostatic | 9dpa | 6471.057736 | 8523.524175 | 7497.290955 | 0.397188167 |
| homeostatic | 9dpa | 70688.12004 | 89270.71466 | 79979.41735 | 0.336741165 |
| homeostatic | 9dpa | 339078.0839 | 228988.4823 | 284033.2831 | -0.566343333 |
| homeostatic | 9dpa | 176.8049843 | 84.70815294 | 130.7565686 | -1.063977942 |
| homeostatic | 9dpa | 116.3655112 | 72.60498413 | 94.48524766 | -0.673367917 |
| homeostatic | 9dpa | 60.90715288 | 27.17928738 | 44.04322013 | -1.177410235 |
| homeostatic | 9dpa | 7.937676997 | 160.3791338 | 84.1584054 | 4.342718618 |
| homeostatic | 9dpa | 130.1902867 | 582.2008739 | 356.1955803 | 2.161669186 |
| homeostatic | 9dpa | 254.2970285 | 124.5013215 | 189.399175 | -1.030072284 |
| homeostatic | 9dpa | 66.6710066 | 35.04474222 | 50.85787441 | -0.937505783 |
| homeostatic | 9dpa | 536.266052 | 382.1301574 | 459.1981047 | -0.487552476 |
| homeostatic | 9dpa | 6061.424892 | 5673.458681 | 5867.441786 | -0.09525191 |
| homeostatic | 9dpa | 1205.771773 | 1717.514159 | 1461.642966 | 0.510103278 |

| | | | | | |
|---|---|---|---|---|---|
| homeostatic | 9dpa | 44.36464424 | 80.11028331 | 62.23746378 | 0.846999789 |
| homeostatic | 9dpa | 19.9938462 | 45.51450441 | 32.75417531 | 1.181707476 |
| homeostatic | 9dpa | 505.8724065 | 348.9469947 | 427.4097006 | -0.537508114 |
| homeostatic | 9dpa | 5087.181415 | 5514.295107 | 5300.738261 | 0.116144634 |
| homeostatic | 9dpa | 77.64559952 | 45.57367967 | 61.60963959 | -0.775044155 |
| homeostatic | 9dpa | 54.68347376 | 86.68327845 | 70.68337611 | 0.671635537 |
| homeostatic | 9dpa | 32.68885091 | 0 | 16.34442546 | -7.561671521 |
| homeostatic | 9dpa | 338.3428865 | 450.8453058 | 394.5940961 | 0.412877904 |
| homeostatic | 9dpa | 44.68299614 | 134.4009208 | 89.54195849 | 1.589510713 |
| homeostatic | 9dpa | 78.51656913 | 33.0095636 | 55.76306637 | -1.258288731 |
| homeostatic | 9dpa | 184.1070766 | 60.00038053 | 122.0537285 | -1.621756217 |
| homeostatic | 9dpa | 116.787861 | 196.4028468 | 156.5953539 | 0.748838795 |
| homeostatic | 9dpa | 139.1985115 | 65.50965937 | 102.3540854 | -1.08966937 |
| homeostatic | 9dpa | 354.1082926 | 512.1695443 | 433.1389185 | 0.533109619 |
| homeostatic | 9dpa | 34.17355281 | 0 | 17.0867764 | -7.625439909 |
| homeostatic | 9dpa | 157.7959654 | 50.50801739 | 104.1519914 | -1.645908765 |
| homeostatic | 9dpa | 918.7186824 | 1244.663271 | 1081.690977 | 0.438230132 |
| homeostatic | 9dpa | 32.15309851 | 0 | 16.07654926 | -7.538076812 |
| homeostatic | 9dpa | 565.818757 | 266.0060791 | 415.9124181 | -1.087413896 |
| homeostatic | 9dpa | 59.64513405 | 93.50805005 | 76.57659205 | 0.649243215 |
| homeostatic | 9dpa | 476.7620316 | 210.1427481 | 343.4523899 | -1.183386588 |
| homeostatic | 9dpa | 2078.356159 | 1823.383784 | 1950.869972 | -0.187959377 |
| homeostatic | 9dpa | 169.241344 | 94.76196681 | 132.0016554 | -0.844329016 |
| homeostatic | 9dpa | 1111.973535 | 1351.842748 | 1231.908142 | 0.281912008 |
| homeostatic | 9dpa | 155.5716226 | 121.5646811 | 138.5681519 | -0.359603272 |
| homeostatic | 9dpa | 110.1225311 | 195.7086427 | 152.9155869 | 0.827294174 |
| homeostatic | 9dpa | 7.458730942 | 86.23705769 | 46.84789432 | 3.51577463 |
| homeostatic | 9dpa | 38.33771687 | 61.41248564 | 49.87510126 | 0.6873687 |
| homeostatic | 9dpa | 59.31157056 | 161.2918085 | 110.3016895 | 1.439099205 |
| homeostatic | 9dpa | 464.6101703 | 305.7597777 | 385.184974 | -0.602192862 |
| homeostatic | 9dpa | 140.2830521 | 68.69840989 | 104.490731 | -1.027138551 |
| homeostatic | 9dpa | 706.1201279 | 1152.594106 | 929.3571171 | 0.706504661 |
| homeostatic | 9dpa | 585.0892816 | 808.3698673 | 696.7295744 | 0.468094071 |
| homeostatic | 9dpa | 0 | 36.03529484 | 18.01764742 | 7.560400856 |
| homeostatic | 9dpa | 1573.702483 | 2164.029897 | 1868.86619 | 0.459867808 |
| homeostatic | 9dpa | 430.0552866 | 339.0704422 | 384.5628644 | -0.347715872 |
| homeostatic | 9dpa | 93.09449898 | 64.96648804 | 79.03049351 | -0.527780539 |
| homeostatic | 9dpa | 325.7113987 | 405.3129628 | 365.5121808 | 0.311558961 |
| homeostatic | 9dpa | 61.05375953 | 2.538090171 | 31.79592485 | -4.603141159 |
| homeostatic | 9dpa | 746.9383738 | 914.8237714 | 830.8810726 | 0.292909215 |
| homeostatic | 9dpa | 371.8916652 | 649.0004066 | 510.4460359 | 0.803605046 |
| homeostatic | 9dpa | 19.2373371 | 47.00181245 | 33.11957477 | 1.298647674 |
| homeostatic | 9dpa | 558.0589381 | 658.1058241 | 608.0823811 | 0.241411771 |
| homeostatic | 9dpa | 750.930974 | 397.7437186 | 574.3373463 | -0.916518833 |
| homeostatic | 9dpa | 283.5694572 | 534.5194143 | 409.0444357 | 0.91373098 |

| | | | | | |
|---|---|---|---|---|---|
| homeostatic | 9dpa | 17236.49032 | 13919.6844 | 15578.08736 | -0.30843768 |
| homeostatic | 9dpa | 14.78558931 | 50.08347764 | 32.43453348 | 1.758834732 |
| homeostatic | 9dpa | 37.02021539 | 14.01361915 | 25.51691727 | -1.376735413 |
| homeostatic | 9dpa | 478.1488705 | 670.7983839 | 574.4736272 | 0.49009457 |
| homeostatic | 9dpa | 229.9534445 | 64.61601907 | 147.2847318 | -1.827379689 |
| homeostatic | 9dpa | 32.47714297 | 0 | 16.23857149 | -7.552121805 |
| homeostatic | 9dpa | 240.8189634 | 305.0623761 | 272.9406697 | 0.347352162 |
| homeostatic | 9dpa | 229.7475857 | 279.4292405 | 254.5884131 | 0.275300421 |
| homeostatic | 9dpa | 3.867162558 | 45.17833681 | 24.52274968 | 3.529111454 |
| homeostatic | 9dpa | 35.00289381 | 58.53470338 | 46.7687986 | 0.730295844 |
| homeostatic | 9dpa | 92.48697004 | 27.12428759 | 59.80562882 | -1.768402341 |
| homeostatic | 9dpa | 330.7041474 | 262.9837933 | 296.8439704 | -0.332923485 |
| homeostatic | 9dpa | 22.21454833 | 90.45190717 | 56.33322775 | 2.024979602 |
| homeostatic | 9dpa | 218.8538154 | 284.0695562 | 251.4616858 | 0.374436557 |
| homeostatic | 9dpa | 141.0113473 | 56.61941612 | 98.81538171 | -1.323991664 |
| homeostatic | 9dpa | 0 | 33.68868484 | 16.84434242 | 7.463767443 |
| homeostatic | 9dpa | 135.7771072 | 81.40617837 | 108.5916428 | -0.746187414 |
| homeostatic | 9dpa | 369.2280372 | 290.5657782 | 329.8969077 | -0.348120548 |
| homeostatic | 9dpa | 32.54673288 | 2.190720469 | 17.36872667 | -3.874848043 |
| homeostatic | 9dpa | 48.49891798 | 23.02956034 | 35.76423916 | -1.055665884 |
| homeostatic | 9dpa | 226.6644227 | 129.1597657 | 177.9120942 | -0.8090603 |
| homeostatic | 9dpa | 108.645027 | 172.5288038 | 140.5869154 | 0.668094342 |
| homeostatic | 9dpa | 1070.840681 | 541.1373174 | 805.9889994 | -0.985437503 |
| homeostatic | 9dpa | 141.657327 | 200.6638745 | 171.1606008 | 0.507602473 |
| homeostatic | 9dpa | 302.414778 | 243.1510858 | 272.7829319 | -0.315966342 |
| homeostatic | 9dpa | 313.2032336 | 646.8829615 | 480.0430976 | 1.047178102 |
| homeostatic | 9dpa | 518.3510315 | 433.7367179 | 476.0438747 | -0.259271793 |
| homeostatic | 9dpa | 31.78807153 | 0 | 15.89403576 | -7.521003453 |
| homeostatic | 9dpa | 414.6395974 | 169.3750408 | 292.0073191 | -1.291018482 |
| homeostatic | 9dpa | 156.5051347 | 71.61303194 | 114.0590833 | -1.123911758 |
| homeostatic | 9dpa | 701.0038577 | 369.9487509 | 535.4763043 | -0.921101285 |
| homeostatic | 9dpa | 88.07838948 | 4.723929881 | 46.40115968 | -4.236649832 |
| homeostatic | 9dpa | 1465.488632 | 1732.080285 | 1598.784458 | 0.240681473 |
| homeostatic | 9dpa | 722.847193 | 877.2742537 | 800.0607233 | 0.28314532 |
| homeostatic | 9dpa | 462.1828757 | 594.2024995 | 528.1926876 | 0.365881277 |
| homeostatic | 9dpa | 461.9534227 | 288.000676 | 374.9770493 | -0.684784697 |
| homeostatic | 9dpa | 772.9530421 | 513.6860412 | 643.3195416 | -0.591670906 |
| homeostatic | 9dpa | 328.6280095 | 428.5643921 | 378.5962008 | 0.384846031 |
| homeostatic | 9dpa | 4012.86824 | 4818.128278 | 4415.498259 | 0.264212394 |
| homeostatic | 9dpa | 32.12980639 | 0 | 16.06490319 | -7.536944675 |
| homeostatic | 9dpa | 409.81188 | 258.8391892 | 334.3255346 | -0.666451481 |
| homeostatic | 9dpa | 154.1361088 | 311.8436964 | 232.9899026 | 1.01422274 |
| homeostatic | 9dpa | 1226.119406 | 1590.197985 | 1408.158695 | 0.375212017 |
| homeostatic | 9dpa | 45.34702106 | 119.5018378 | 82.42442941 | 1.401758895 |
| homeostatic | 9dpa | 56.31644127 | 29.90303345 | 43.10973736 | -0.920624018 |

| | | | | | |
|---|---|---|---|---|---|
| homeostatic | 9dpa | 0 | 35.15466866 | 17.57733433 | 7.525061647 |
| homeostatic | 9dpa | 32.00161328 | 2.179039548 | 17.09032642 | -3.894281598 |
| homeostatic | 9dpa | 376.3835533 | 272.3983155 | 324.3909344 | -0.471899806 |
| homeostatic | 9dpa | 146.1181408 | 98.30083481 | 122.2094878 | -0.569558427 |
| homeostatic | 9dpa | 2426.920614 | 1389.774738 | 1908.347676 | -0.804806446 |
| homeostatic | 9dpa | 150.7208177 | 254.1654672 | 202.4431425 | 0.752487408 |
| homeostatic | 9dpa | 587.6487382 | 730.4675605 | 659.0581494 | 0.317353662 |
| homeostatic | 9dpa | 55.23105157 | 82.32205325 | 68.77655241 | 0.577890462 |
| homeostatic | 9dpa | 97.23341646 | 139.8166275 | 118.525022 | 0.517448338 |
| homeostatic | 9dpa | 65.50340298 | 3.720292831 | 34.6118479 | -4.147098977 |
| homeostatic | 9dpa | 230.5430652 | 314.8194495 | 272.6812573 | 0.448220097 |
| homeostatic | 9dpa | 315.7894769 | 440.5224126 | 378.1559447 | 0.4795529 |
| homeostatic | 9dpa | 91.17923119 | 56.844217 | 74.01172409 | -0.679565473 |
| homeostatic | 9dpa | 0 | 33.58688042 | 16.79344021 | 7.459176826 |
| homeostatic | 9dpa | 213.4600836 | 148.8205454 | 181.1403145 | -0.528744539 |
| homeostatic | 9dpa | 224.073372 | 141.4739756 | 182.7736738 | -0.664989889 |
| homeostatic | 9dpa | 642.5266797 | 532.2898074 | 587.4082435 | -0.274581844 |
| homeostatic | 9dpa | 125.6780622 | 93.58350734 | 109.6307848 | -0.431854498 |
| homeostatic | 9dpa | 35.15774378 | 16.93784121 | 26.0477925 | -1.033403097 |
| homeostatic | 9dpa | 400.0975811 | 459.6407493 | 429.8691652 | 0.201396301 |
| homeostatic | 9dpa | 241.2428684 | 187.2183129 | 214.2305906 | -0.359646293 |
| homeostatic | 9dpa | 32.85383955 | 14.13608813 | 23.49496384 | -1.198415845 |
| homeostatic | 9dpa | 83.46345379 | 52.69306337 | 68.07825858 | -0.671827324 |
| homeostatic | 9dpa | 26967.35646 | 22204.42582 | 24585.89114 | -0.280369222 |
| homeostatic | 9dpa | 61.78574253 | 34.79286308 | 48.2893028 | -0.854386265 |
| homeostatic | 9dpa | 134.3904736 | 77.82640544 | 106.1084395 | -0.783260818 |
| homeostatic | 9dpa | 31.61987875 | 0 | 15.80993937 | -7.514042841 |
| homeostatic | 9dpa | 103.1989596 | 68.49357299 | 85.84626631 | -0.611623063 |
| homeostatic | 9dpa | 149.9583966 | 0 | 74.97919832 | -9.759051602 |
| homeostatic | 9dpa | 32.54511531 | 0 | 16.27255765 | -7.555045273 |
| homeostatic | 9dpa | 280.0106834 | 350.2060296 | 315.1083565 | 0.326645988 |
| homeostatic | 9dpa | 1353.914454 | 1539.27098 | 1446.592717 | 0.18560368 |
| homeostatic | 9dpa | 387.2911018 | 208.5929353 | 297.9420186 | -0.895033077 |
| homeostatic | 9dpa | 94.33701936 | 56.92123947 | 75.62912942 | -0.724453276 |
| homeostatic | 9dpa | 0 | 32.59503437 | 16.29751719 | 7.416653363 |
| homeostatic | 9dpa | 0 | 37.80068049 | 18.90034024 | 7.629178932 |
| homeostatic | 9dpa | 765.0031159 | 671.1895303 | 718.0963231 | -0.186251472 |
| homeostatic | 9dpa | 65.29750504 | 17.89307041 | 41.59528772 | -1.861445089 |
| homeostatic | 9dpa | 143.0644154 | 180.4561506 | 161.760283 | 0.339039079 |
| homeostatic | 9dpa | 1377.110231 | 910.1351517 | 1143.622692 | -0.597456031 |
| homeostatic | 9dpa | 30.47356882 | 0 | 15.23678441 | -7.460603511 |
| homeostatic | 9dpa | 9812.475012 | 12706.12413 | 11259.29957 | 0.372673465 |
| homeostatic | 9dpa | 63.18107513 | 18.97157672 | 41.07632593 | -1.75723215 |
| homeostatic | 9dpa | 74.19089675 | 228.6137546 | 151.4023257 | 1.624292386 |
| homeostatic | 9dpa | 270.7975347 | 158.1724361 | 214.4849854 | -0.77510763 |

| | | | | | |
|---|---|---|---|---|---|
| homeostatic | 9dpa | 51.21059493 | 110.2757599 | 80.74317742 | 1.101709651 |
| homeostatic | 9dpa | 72.80163996 | 43.16660376 | 57.98412186 | -0.759029498 |
| homeostatic | 9dpa | 71.54397363 | 22.85741027 | 47.20069195 | -1.65244406 |
| homeostatic | 9dpa | 262.0446019 | 353.799244 | 307.9219229 | 0.439832373 |
| homeostatic | 9dpa | 465.713925 | 385.6630301 | 425.6884776 | -0.272082259 |
| homeostatic | 9dpa | 84.83455602 | 14.2200511 | 49.52730356 | -2.583926129 |
| homeostatic | 9dpa | 488.5187287 | 699.7977984 | 594.1582636 | 0.519520038 |
| homeostatic | 9dpa | 1914.564132 | 1381.97451 | 1648.269321 | -0.471558783 |
| homeostatic | 9dpa | 1692.833837 | 2590.403324 | 2141.61858 | 0.613422262 |
| homeostatic | 9dpa | 245.470302 | 184.3887253 | 214.9295136 | -0.404807743 |
| homeostatic | 9dpa | 94.64731262 | 167.9902818 | 131.3187972 | 0.827771296 |
| homeostatic | 9dpa | 55.97852528 | 21.99084446 | 38.98468487 | -1.372593124 |
| homeostatic | 9dpa | 145.6961519 | 234.5004834 | 190.0983177 | 0.689297828 |
| homeostatic | 9dpa | 146.9168926 | 0 | 73.45844629 | -9.72951935 |
| homeostatic | 9dpa | 440.95703 | 301.7649018 | 371.3609659 | -0.547301059 |
| homeostatic | 9dpa | 0 | 40.43500769 | 20.21750384 | 7.726964025 |
| homeostatic | 9dpa | 30.40181965 | 0 | 15.20090982 | -7.457216339 |
| homeostatic | 9dpa | 120.4616206 | 161.9237022 | 141.1926614 | 0.433391578 |
| homeostatic | 9dpa | 1236.418229 | 1554.289077 | 1395.353653 | 0.330310552 |
| homeostatic | 9dpa | 31.1908552 | 0 | 15.5954276 | -7.493381657 |
| homeostatic | 9dpa | 370.5874398 | 124.2401869 | 247.4138134 | -1.576428674 |
| homeostatic | 9dpa | 656.3916243 | 560.8066554 | 608.5991399 | -0.228649265 |
| homeostatic | 9dpa | 4737.555661 | 3250.773896 | 3994.164778 | -0.543557689 |
| homeostatic | 9dpa | 80.80062209 | 330.4320937 | 205.6163579 | 2.031232372 |
| homeostatic | 9dpa | 62.38684685 | 111.7017172 | 87.04428205 | 0.84051641 |
| homeostatic | 9dpa | 4797.309745 | 3906.196887 | 4351.753316 | -0.296851368 |
| homeostatic | 9dpa | 80.36574174 | 47.94502406 | 64.1553829 | -0.7409826 |
| homeostatic | 9dpa | 73.10872761 | 42.99452117 | 58.05162439 | -0.788176826 |
| homeostatic | 9dpa | 327.8090398 | 249.7989352 | 288.8039875 | -0.38971087 |
| homeostatic | 9dpa | 1187.334115 | 1467.866352 | 1327.600234 | 0.306119463 |
| homeostatic | 9dpa | 606.7719032 | 965.0042311 | 785.8880672 | 0.669217393 |
| homeostatic | 9dpa | 0 | 32.97254119 | 16.48627059 | 7.433566952 |
| homeostatic | 9dpa | 766.8107998 | 902.6113489 | 834.7110744 | 0.237207759 |
| homeostatic | 9dpa | 214.6427029 | 264.7879977 | 239.7153503 | 0.301486423 |
| homeostatic | 9dpa | 87.73603434 | 27.19180827 | 57.4639213 | -1.705282231 |
| homeostatic | 9dpa | 103.5944826 | 183.6784899 | 143.6364862 | 0.821866828 |
| homeostatic | 9dpa | 143.8728582 | 0 | 71.9364291 | -9.699322885 |
| homeostatic | 9dpa | 0 | 32.33393955 | 16.16696977 | 7.404940431 |
| homeostatic | 9dpa | 0 | 32.92543288 | 16.46271644 | 7.4310015 |
| homeostatic | 9dpa | 229.910318 | 84.50181038 | 157.2060642 | -1.445737111 |
| homeostatic | 9dpa | 165.8766054 | 51.29177945 | 108.5841924 | -1.693192541 |
| homeostatic | 9dpa | 321.9901668 | 396.5101758 | 359.2501713 | 0.29972856 |
| homeostatic | 9dpa | 0 | 32.9329052 | 16.4664526 | 7.431930217 |
| homeostatic | 9dpa | 37.27397547 | 15.75898594 | 26.51648071 | -1.262677371 |
| homeostatic | 9dpa | 31.71915016 | 0 | 15.85957508 | -7.51771543 |

| | | | | | |
|---|---|---|---|---|---|
| homeostatic | 9dpa | 7.20505293 | 39.93010713 | 23.56758003 | 2.465345634 |
| homeostatic | 9dpa | 141.3086904 | 63.75160972 | 102.53015 | -1.142635448 |
| homeostatic | 9dpa | 62.69029183 | 179.7406259 | 121.2154588 | 1.519615207 |
| homeostatic | 9dpa | 246.6535114 | 301.8059949 | 274.2297531 | 0.292876441 |
| homeostatic | 9dpa | 115.651873 | 78.74588359 | 97.19887828 | -0.553862731 |
| homeostatic | 9dpa | 66.5605871 | 10.00735794 | 38.28397252 | -2.707747473 |
| homeostatic | 9dpa | 0 | 34.09174703 | 17.04587352 | 7.480335268 |
| homeostatic | 9dpa | 203.5663794 | 277.9531259 | 240.7597526 | 0.444234621 |
| homeostatic | 9dpa | 256.8302951 | 171.0244095 | 213.9273523 | -0.583786336 |
| homeostatic | 9dpa | 963.0426422 | 686.0573903 | 824.5500162 | -0.488521038 |
| homeostatic | 9dpa | 6.743219923 | 48.00829219 | 27.37575605 | 2.820776388 |
| homeostatic | 9dpa | 242.0789067 | 113.1045745 | 177.5917406 | -1.097891442 |
| homeostatic | 9dpa | 64.48696237 | 36.87947627 | 50.68321932 | -0.812433832 |
| homeostatic | 9dpa | 116.7986517 | 81.44685372 | 99.12275271 | -0.519484264 |
| homeostatic | 9dpa | 170.6332816 | 562.3420831 | 366.4876824 | 1.7197214 |
| homeostatic | 9dpa | 80.10849941 | 38.36387485 | 59.23618713 | -1.058660767 |
| homeostatic | 9dpa | 1031.522369 | 849.0981334 | 940.3102513 | -0.277132469 |
| homeostatic | 9dpa | 103.360716 | 7.306715419 | 55.33371571 | -3.804992539 |
| homeostatic | 9dpa | 1.941321684 | 39.82453887 | 20.88293028 | 4.334829051 |
| homeostatic | 9dpa | 20.2773758 | 68.12520059 | 44.20128819 | 1.748608225 |
| homeostatic | 9dpa | 69.98689239 | 40.71170196 | 55.34929717 | -0.789714868 |
| homeostatic | 9dpa | 184.4357704 | 113.7813226 | 149.1085465 | -0.702097496 |
| homeostatic | 9dpa | 253.4440155 | 184.0813385 | 218.762677 | -0.468268142 |
| homeostatic | 9dpa | 74.90603351 | 34.30145605 | 54.60374478 | -1.130052038 |
| homeostatic | 9dpa | 0 | 32.66085646 | 16.33042823 | 7.419308591 |
| homeostatic | 9dpa | 430.8323417 | 288.4580009 | 359.6451713 | -0.582144156 |
| homeostatic | 9dpa | 133.3201227 | 180.6657773 | 156.99295 | 0.438637676 |
| homeostatic | 9dpa | 4434.437243 | 2499.326426 | 3466.881835 | -0.82694079 |
| homeostatic | 9dpa | 174.5126895 | 51.55206142 | 113.0323755 | -1.755071883 |
| homeostatic | 9dpa | 26.70138587 | 70.19624358 | 48.44881473 | 1.396949967 |
| homeostatic | 9dpa | 483.8427505 | 967.2019343 | 725.5223424 | 0.999189821 |
| homeostatic | 9dpa | 78.61368899 | 12.95356833 | 45.78362866 | -2.60291524 |
| homeostatic | 9dpa | 8.341220894 | 59.10594485 | 33.72358287 | 2.808652657 |
| homeostatic | 9dpa | 12.06035839 | 31.89002645 | 21.97519242 | 1.399534738 |
| homeostatic | 9dpa | 2652.217421 | 3040.6615 | 2846.439461 | 0.197924772 |
| homeostatic | 9dpa | 0 | 33.14586236 | 16.57293118 | 7.440480967 |
| homeostatic | 9dpa | 151.1242034 | 111.0098891 | 131.0670463 | -0.440201302 |
| homeostatic | 9dpa | 476.6965941 | 638.9953028 | 557.8459484 | 0.42341598 |
| homeostatic | 9dpa | 763.3186244 | 559.3214394 | 661.3200319 | -0.449414947 |
| homeostatic | 9dpa | 97.25743849 | 135.4632846 | 116.3603615 | 0.476387041 |
| homeostatic | 9dpa | 1950.333854 | 1454.713092 | 1702.523473 | -0.423048419 |
| homeostatic | 9dpa | 52.81509383 | 23.68340428 | 38.24924905 | -1.13295985 |
| homeostatic | 9dpa | 289.0474696 | 153.6165672 | 221.3320184 | -0.91190406 |
| homeostatic | 9dpa | 754.8757388 | 922.0556043 | 838.4656716 | 0.288504451 |
| homeostatic | 9dpa | 2976.64287 | 4234.407184 | 3605.525027 | 0.508496966 |

| | | | | | |
|---|---|---|---|---|---|
| homeostatic | 9dpa | 33.47915741 | 60.31402372 | 46.89659056 | 0.855770775 |
| homeostatic | 9dpa | 36.00683927 | 16.30899532 | 26.1579173 | -1.117104102 |
| homeostatic | 9dpa | 60.6479342 | 129.5526447 | 95.10028945 | 1.096248498 |
| homeostatic | 9dpa | 25.58384769 | 63.73709942 | 44.66047355 | 1.307662402 |
| homeostatic | 9dpa | 81.15086546 | 26.97883487 | 54.06485016 | -1.576962592 |
| homeostatic | 9dpa | 151.5060855 | 97.88780682 | 124.6969461 | -0.623769574 |
| homeostatic | 9dpa | 327.4378019 | 247.1526826 | 287.2952422 | -0.406427085 |
| homeostatic | 9dpa | 175.8942053 | 802.3874796 | 489.1408424 | 2.189668217 |
| homeostatic | 9dpa | 98.2171835 | 130.8697873 | 114.5434854 | 0.416288014 |
| homeostatic | 9dpa | 37.33409074 | 62.0003577 | 49.66722422 | 0.732443967 |
| homeostatic | 9dpa | 139.059523 | 0 | 69.52976152 | -9.650229303 |
| homeostatic | 9dpa | 252.7218076 | 163.0198894 | 207.8708485 | -0.636040757 |
| homeostatic | 9dpa | 31998.62474 | 20072.30192 | 26035.46333 | -0.672845671 |
| homeostatic | 9dpa | 35.46708283 | 8.471617163 | 21.96935 | -2.078990289 |
| homeostatic | 9dpa | 866.9485751 | 572.3998192 | 719.6741971 | -0.600065786 |
| homeostatic | 9dpa | 372.6898268 | 573.4327082 | 473.0612675 | 0.622653028 |
| homeostatic | 9dpa | 275.6353967 | 194.6556915 | 235.1455441 | -0.501709989 |
| homeostatic | 9dpa | 118.9612026 | 280.6470671 | 199.8041348 | 1.241182895 |
| homeostatic | 9dpa | 963.117214 | 465.423542 | 714.270378 | -1.049795173 |
| homeostatic | 9dpa | 147.5100023 | 62.91204791 | 105.2110251 | -1.218350614 |
| homeostatic | 9dpa | 132.8904743 | 82.73934255 | 107.8149084 | -0.683039223 |
| homeostatic | 9dpa | 30.58738303 | 0 | 15.29369151 | -7.465706944 |
| homeostatic | 9dpa | 232.6559362 | 315.6508914 | 274.1534138 | 0.442463315 |
| homeostatic | 9dpa | 98.08252814 | 68.86848212 | 83.47550513 | -0.506611709 |
| homeostatic | 9dpa | 63.96263753 | 26.88164714 | 45.42214234 | -1.232624375 |
| homeostatic | 9dpa | 76.75335046 | 2.838432056 | 39.79589126 | -4.698881875 |
| homeostatic | 9dpa | 259.3812537 | 332.2522671 | 295.8167604 | 0.363347644 |
| homeostatic | 9dpa | 93.59522332 | 63.73779905 | 78.66651119 | -0.551378264 |
| homeostatic | 9dpa | 78.57261255 | 223.6416266 | 151.1071196 | 1.511077508 |
| homeostatic | 9dpa | 7.30937872 | 47.06808295 | 27.18873083 | 2.679481293 |
| homeostatic | 9dpa | 2040.446305 | 2377.632652 | 2209.039478 | 0.221448731 |
| homeostatic | 9dpa | 491.7128538 | 646.4473731 | 569.0801135 | 0.397616018 |
| homeostatic | 9dpa | 252.8350749 | 203.7659745 | 228.3005247 | -0.316985376 |
| homeostatic | 9dpa | 619.1280774 | 428.560835 | 523.8444562 | -0.527280004 |
| homeostatic | 9dpa | 31.31914197 | 0 | 15.65957098 | -7.499577867 |
| homeostatic | 9dpa | 1153.70732 | 1363.491574 | 1258.599447 | 0.240733024 |
| homeostatic | 9dpa | 91.65084003 | 43.32182918 | 67.4863346 | -1.070013605 |
| homeostatic | 9dpa | 424.4844682 | 549.3981128 | 486.9412905 | 0.376753367 |
| homeostatic | 9dpa | 140.9322087 | 96.48130123 | 118.706755 | -0.553886089 |
| homeostatic | 9dpa | 231.343562 | 180.0511931 | 205.6973775 | -0.355168779 |
| homeostatic | 9dpa | 56.78439465 | 124.2447704 | 90.51458252 | 1.13045211 |
| homeostatic | 9dpa | 44.78292746 | 79.84857799 | 62.31575272 | 0.841093654 |
| homeostatic | 9dpa | 218.2653798 | 154.3389522 | 186.302166 | -0.506007809 |
| homeostatic | 9dpa | 621.8187847 | 514.9376886 | 568.3782366 | -0.276483709 |
| homeostatic | 9dpa | 232.1989061 | 355.0063995 | 293.6026528 | 0.617678869 |

| | | | | | |
|---|---|---|---|---|---|
| homeostatic | 9dpa | 2360.226789 | 1880.324622 | 2120.275706 | -0.328717446 |
| homeostatic | 9dpa | 373.556742 | 283.5474013 | 328.5520716 | -0.397401874 |
| homeostatic | 9dpa | 338.8678408 | 411.127374 | 374.9976074 | 0.277813356 |
| homeostatic | 9dpa | 267.8259801 | 341.7237537 | 304.7748669 | 0.352615119 |
| homeostatic | 9dpa | 481.0248388 | 356.8730537 | 418.9489463 | -0.426652716 |
| homeostatic | 9dpa | 12.68371221 | 31.96586482 | 22.32478851 | 1.332503412 |
| homeostatic | 9dpa | 1100.181018 | 628.9219221 | 864.5514699 | -0.806369206 |
| homeostatic | 9dpa | 907.2449901 | 1224.685338 | 1065.965164 | 0.433474788 |
| homeostatic | 9dpa | 99.25910464 | 46.51461979 | 72.88686221 | -1.090870006 |
| homeostatic | 9dpa | 91.21057519 | 60.90212707 | 76.05635113 | -0.570373915 |
| homeostatic | 9dpa | 36.68181111 | 127.9271935 | 82.30450231 | 1.79878367 |
| homeostatic | 9dpa | 483.6206651 | 382.3767647 | 432.9987149 | -0.337448828 |
| homeostatic | 9dpa | 0 | 34.72500604 | 17.36250302 | 7.508001439 |
| homeostatic | 9dpa | 29.85096593 | 0 | 14.92548296 | -7.430594085 |
| homeostatic | 9dpa | 511.1697918 | 417.2811911 | 464.2254915 | -0.289974847 |
| homeostatic | 9dpa | 406.6523332 | 314.1105391 | 360.3814361 | -0.375367832 |
| homeostatic | 9dpa | 123.8554471 | 267.7075593 | 195.7815032 | 1.111323003 |
| homeostatic | 9dpa | 472.4347009 | 370.1041074 | 421.2694042 | -0.349952835 |
| homeostatic | 9dpa | 420.3859983 | 345.1560699 | 382.7710341 | -0.284067897 |
| homeostatic | 9dpa | 239.0572536 | 183.9063419 | 211.4817978 | -0.372648651 |
| homeostatic | 9dpa | 370.5553344 | 657.0395442 | 513.7974393 | 0.824537477 |
| homeostatic | 9dpa | 299.5938678 | 470.6931418 | 385.1435048 | 0.649645563 |
| homeostatic | 9dpa | 18.14372551 | 42.6492368 | 30.39648116 | 1.215115848 |
| homeostatic | 9dpa | 1091.938023 | 972.881652 | 1032.409837 | -0.164737608 |
| homeostatic | 9dpa | 994.2098131 | 1215.346515 | 1104.778164 | 0.2903668 |
| homeostatic | 9dpa | 30.63583902 | 15.09365883 | 22.86474893 | -1.022798969 |
| homeostatic | 9dpa | 2287.922413 | 1655.115397 | 1971.518905 | -0.466961723 |
| homeostatic | 9dpa | 984.941882 | 847.4278212 | 916.1848516 | -0.218983229 |
| homeostatic | 9dpa | 237.7464943 | 113.338687 | 175.5425906 | -1.065630283 |
| homeostatic | 9dpa | 1056.03459 | 1204.78654 | 1130.410565 | 0.191843683 |
| homeostatic | 9dpa | 151.5382465 | 48.99141078 | 100.2648286 | -1.639927903 |
| homeostatic | 9dpa | 35.96755791 | 71.03168269 | 53.4996203 | 0.988439894 |
| homeostatic | 9dpa | 290.379059 | 226.5908549 | 258.484957 | -0.353227047 |
| homeostatic | 9dpa | 5.845883629 | 39.36301011 | 22.60444687 | 2.748854752 |
| homeostatic | 9dpa | 48.59187532 | 28.31562145 | 38.45374838 | -0.780315661 |
| homeostatic | 9dpa | 27.35444421 | 4.574833575 | 15.96463889 | -2.540811444 |
| homeostatic | 9dpa | 1017.720865 | 1303.849792 | 1160.785328 | 0.358945397 |
| homeostatic | 9dpa | 393.3734798 | 295.5888273 | 344.4811536 | -0.417164632 |
| homeostatic | 9dpa | 966.0097412 | 769.8231186 | 867.9164299 | -0.328109062 |
| homeostatic | 9dpa | 508.5977458 | 438.5790569 | 473.5884013 | -0.209089488 |
| homeostatic | 9dpa | 140.3729633 | 207.9304991 | 174.1517312 | 0.571985412 |
| homeostatic | 9dpa | 176.1643269 | 140.0655078 | 158.1149174 | -0.334419667 |
| homeostatic | 9dpa | 1664.75231 | 1284.310124 | 1474.531217 | -0.374986741 |
| homeostatic | 9dpa | 84.14642604 | 11.14584411 | 47.64613508 | -2.926289429 |
| homeostatic | 9dpa | 0 | 31.49241793 | 15.74620896 | 7.366591501 |

| | | | | | |
|---|---|---|---|---|---|
| homeostatic | 9dpa | 1145.749802 | 923.9410471 | 1034.845424 | -0.311584418 |
| homeostatic | 9dpa | 47.44545643 | 131.7395634 | 89.59250994 | 1.475598277 |
| homeostatic | 9dpa | 208.0558063 | 152.4796284 | 180.2677174 | -0.444562958 |
| homeostatic | 9dpa | 119.2494151 | 209.3114865 | 164.2804508 | 0.805765639 |
| homeostatic | 9dpa | 29.12394422 | 0 | 14.56197211 | -7.395190444 |
| homeostatic | 9dpa | 98.21875316 | 152.4918354 | 125.3552943 | 0.628891645 |
| homeostatic | 9dpa | 100.5716104 | 163.1413885 | 131.8564995 | 0.700941802 |
| homeostatic | 9dpa | 117.623336 | 72.95518675 | 95.28926138 | -0.683407271 |
| homeostatic | 9dpa | 65.17064617 | 16.00871045 | 40.58967831 | -2.016037279 |
| homeostatic | 9dpa | 2256.784442 | 2628.010727 | 2442.397584 | 0.220978318 |
| homeostatic | 9dpa | 92.07092268 | 129.9548991 | 111.0129109 | 0.487346657 |
| homeostatic | 9dpa | 0 | 32.93535774 | 16.46767887 | 7.432163454 |
| homeostatic | 9dpa | 0 | 30.27329918 | 15.13664959 | 7.310822154 |
| homeostatic | 9dpa | 458.6863485 | 336.2508418 | 397.4685951 | -0.447153536 |
| homeostatic | 9dpa | 767.632195 | 957.951598 | 862.7918965 | 0.321169348 |
| homeostatic | 9dpa | 114.1992407 | 217.8124766 | 166.0058587 | 0.936096474 |
| homeostatic | 9dpa | 870.8166236 | 1273.490055 | 1072.153339 | 0.549124646 |
| homeostatic | 9dpa | 1187.261823 | 1376.926613 | 1282.094218 | 0.216712608 |
| homeostatic | 9dpa | 95.67596144 | 68.52620493 | 82.10108319 | -0.49111363 |
| homeostatic | 9dpa | 130.3765933 | 81.88857965 | 106.1325865 | -0.683002279 |
| homeostatic | 9dpa | 31.50828486 | 6.282641819 | 18.89546334 | -2.348103017 |
| homeostatic | 9dpa | 963.0180537 | 790.2358227 | 876.6269382 | -0.28803862 |
| homeostatic | 9dpa | 566.940214 | 795.7777298 | 681.3589719 | 0.489767545 |
| homeostatic | 9dpa | 4384.27871 | 3396.530829 | 3890.40477 | -0.368077714 |
| homeostatic | 9dpa | 479.4990822 | 319.9461403 | 399.7226113 | -0.586956664 |
| homeostatic | 9dpa | 30.16290108 | 13.82156001 | 21.99223055 | -1.139393306 |
| homeostatic | 9dpa | 59.12045816 | 213.3132126 | 136.2168354 | 1.852529623 |
| homeostatic | 9dpa | 2546.305076 | 2222.334464 | 2384.31977 | -0.195193736 |
| homeostatic | 9dpa | 74.6501074 | 143.0486687 | 108.8493881 | 0.942472644 |
| homeostatic | 9dpa | 43.47786049 | 67.00271909 | 55.24028979 | 0.637378754 |
| homeostatic | 9dpa | 106.5812358 | 306.0551225 | 206.3181792 | 1.520993041 |
| homeostatic | 9dpa | 9566.128466 | 11294.62277 | 10430.37562 | 0.239706544 |
| homeostatic | 9dpa | 285.7586466 | 223.1739771 | 254.4663118 | -0.359714451 |
| homeostatic | 9dpa | 38388.68506 | 20429.69701 | 29409.19103 | -0.910037451 |
| homeostatic | 9dpa | 0 | 30.54725873 | 15.27362937 | 7.32293186 |
| homeostatic | 9dpa | 12.94591807 | 64.51573771 | 38.73082789 | 2.314544225 |
| homeostatic | 9dpa | 1656.648316 | 1911.96562 | 1784.306968 | 0.20785836 |
| homeostatic | 9dpa | 126.328975 | 191.5392183 | 158.9340967 | 0.606654402 |
| homeostatic | 9dpa | 12.50573336 | 65.18523901 | 38.84548619 | 2.39032359 |
| homeostatic | 9dpa | 2.254991749 | 49.12991254 | 25.69245215 | 4.406604884 |
| homeostatic | 9dpa | 26.31847542 | 1.015236068 | 13.66685575 | -4.730194654 |
| homeostatic | 9dpa | 248.8309058 | 201.4263803 | 225.1286431 | -0.306639567 |
| homeostatic | 9dpa | 320.7756959 | 193.2063872 | 256.9910416 | -0.734025137 |
| homeostatic | 9dpa | 4569.307574 | 3644.970143 | 4107.138858 | -0.32650585 |
| homeostatic | 9dpa | 0 | 33.78953199 | 16.89476599 | 7.467361482 |

| | | | | | |
|---|---|---|---|---|---|
| homeostatic | 9dpa | 7.233556333 | 205.2848772 | 106.2592167 | 4.832104146 |
| homeostatic | 9dpa | 46.2328213 | 28.42642209 | 37.32962169 | -0.702930685 |
| homeostatic | 9dpa | 297.8051236 | 222.4013339 | 260.1032288 | -0.42279605 |
| homeostatic | 9dpa | 6.587956964 | 61.82819527 | 34.20807612 | 3.235003324 |
| homeostatic | 9dpa | 309.7579622 | 407.8431282 | 358.8005452 | 0.399933455 |
| homeostatic | 9dpa | 213.2544778 | 174.4126207 | 193.8335492 | -0.293697406 |
| homeostatic | 9dpa | 659.0017452 | 791.3688264 | 725.1852858 | 0.264963516 |
| homeostatic | 9dpa | 1221.856896 | 1433.590872 | 1327.723884 | 0.230892716 |
| homeostatic | 9dpa | 228.2061995 | 322.4943473 | 275.3502734 | 0.499157817 |
| homeostatic | 9dpa | 166.3484822 | 85.97568672 | 126.1620844 | -0.947623747 |
| homeostatic | 9dpa | 365.7274755 | 255.0383507 | 310.3829131 | -0.523155666 |
| homeostatic | 9dpa | 163.8014577 | 105.4392974 | 134.6203776 | -0.642907371 |
| homeostatic | 9dpa | 1933.306189 | 2261.123734 | 2097.214961 | 0.226736719 |
| homeostatic | 9dpa | 42.40752001 | 12.33884119 | 27.3731806 | -1.798386648 |
| homeostatic | 9dpa | 101.4865305 | 63.76181823 | 82.62417438 | -0.662680201 |
| homeostatic | 9dpa | 3253.983646 | 4136.609723 | 3695.296684 | 0.346603661 |
| homeostatic | 9dpa | 193.6903133 | 292.3882821 | 243.0392977 | 0.592470784 |
| homeostatic | 9dpa | 206.1042497 | 96.01423946 | 151.0592446 | -1.097850093 |
| homeostatic | 9dpa | 17.92100477 | 66.6587289 | 42.28986684 | 1.901713898 |
| homeostatic | 9dpa | 42.65062011 | 76.0792484 | 59.36493426 | 0.82406964 |
| homeostatic | 9dpa | 688.3461329 | 853.620481 | 770.983307 | 0.313611224 |
| homeostatic | 9dpa | 0 | 29.91482628 | 14.95741314 | 7.29296341 |
| homeostatic | 9dpa | 147.5311962 | 199.6062777 | 173.5687369 | 0.432366573 |
| homeostatic | 9dpa | 2428.888293 | 2074.54636 | 2251.717326 | -0.227725672 |
| homeostatic | 9dpa | 1579.685764 | 2044.528195 | 1812.10698 | 0.372036888 |
| homeostatic | 9dpa | 89.9837873 | 57.64703092 | 73.81540911 | -0.654865684 |
| homeostatic | 9dpa | 1168.395443 | 769.8407273 | 969.118085 | -0.601641343 |
| homeostatic | 9dpa | 345.7012886 | 437.4455103 | 391.5733994 | 0.344985994 |
| homeostatic | 9dpa | 443.2253772 | 341.4658644 | 392.3456208 | -0.383733071 |
| homeostatic | 9dpa | 1300.940364 | 2029.819417 | 1665.379891 | 0.641967466 |
| homeostatic | 9dpa | 219.7195327 | 553.3989291 | 386.5592309 | 1.333379918 |
| homeostatic | 9dpa | 0 | 31.48102808 | 15.74051404 | 7.365842067 |
| homeostatic | 9dpa | 125.9208753 | 92.78330551 | 109.3520904 | -0.444754149 |
| homeostatic | 9dpa | 534.2477276 | 336.2030481 | 435.2253879 | -0.669976252 |
| homeostatic | 9dpa | 0 | 28.8177291 | 14.40886455 | 7.239854467 |
| homeostatic | 9dpa | 234.2031055 | 323.3750668 | 278.7890862 | 0.468028515 |
| homeostatic | 9dpa | 117.3780384 | 68.42009777 | 92.89906807 | -0.787734621 |
| homeostatic | 9dpa | 2881.983735 | 3286.959604 | 3084.471669 | 0.190844407 |
| homeostatic | 9dpa | 0 | 29.64469899 | 14.8223495 | 7.280604189 |
| homeostatic | 9dpa | 102.3218228 | 47.77794021 | 75.04988149 | -1.089071885 |
| homeostatic | 9dpa | 188.679217 | 136.1065999 | 162.3929084 | -0.478930025 |
| homeostatic | 9dpa | 1901.322173 | 2949.432798 | 2425.377485 | 0.633620112 |
| homeostatic | 9dpa | 807.8229477 | 632.9672976 | 720.3951226 | -0.349978955 |
| homeostatic | 9dpa | 98.47512511 | 148.9703879 | 123.7227565 | 0.597164674 |
| homeostatic | 9dpa | 50.82091579 | 84.1857519 | 67.50333384 | 0.719492723 |

| | | | | | |
|---|---|---|---|---|---|
| homeostatic | 9dpa | 839.4743699 | 629.376431 | 734.4254004 | -0.417654687 |
| homeostatic | 9dpa | 0 | 28.78204554 | 14.39102277 | 7.237760532 |
| homeostatic | 9dpa | 35.11341246 | 88.53847081 | 61.82594163 | 1.340178265 |
| homeostatic | 9dpa | 112.729093 | 73.48086376 | 93.10497838 | -0.61184688 |
| homeostatic | 9dpa | 46.39149627 | 20.7501953 | 33.57084579 | -1.162171982 |
| homeostatic | 9dpa | 571.3661702 | 1046.621014 | 808.9935923 | 0.872968731 |
| homeostatic | 9dpa | 115.7284887 | 158.931963 | 137.3302258 | 0.46483186 |
| homeostatic | 9dpa | 192.153117 | 114.3728786 | 153.2629978 | -0.746865605 |
| homeostatic | 9dpa | 349.6435358 | 159.9097682 | 254.776652 | -1.128015809 |
| homeostatic | 9dpa | 124.6070608 | 42.39289799 | 83.4999794 | -1.547248448 |
| homeostatic | 9dpa | 5512.638218 | 6725.051348 | 6118.844783 | 0.286999709 |
| homeostatic | 9dpa | 2215.104491 | 2853.729587 | 2534.417039 | 0.365677921 |
| homeostatic | 9dpa | 956.2916267 | 832.7942595 | 894.5429431 | -0.20338698 |
| homeostatic | 9dpa | 137.6393277 | 280.9795927 | 209.3094602 | 1.029074159 |
| homeostatic | 9dpa | 83.84917705 | 116.1118028 | 99.98048993 | 0.472251332 |
| homeostatic | 9dpa | 3043.937984 | 2735.682016 | 2889.81 | -0.155441226 |
| homeostatic | 9dpa | 358.1303653 | 483.3893503 | 420.7598578 | 0.434186113 |
| homeostatic | 9dpa | 633.6928647 | 192.7836586 | 413.2382617 | -1.719541992 |
| homeostatic | 9dpa | 82.73713903 | 51.52000238 | 67.1285707 | -0.696874284 |
| homeostatic | 9dpa | 110.8492238 | 144.6317856 | 127.7405047 | 0.388817186 |
| homeostatic | 9dpa | 448.5476025 | 574.948852 | 511.7482273 | 0.356100106 |
| homeostatic | 9dpa | 81.74637418 | 49.82518154 | 65.78577786 | -0.720809489 |
| homeostatic | 9dpa | 2479.269057 | 3152.375985 | 2815.822521 | 0.347331462 |
| homeostatic | 9dpa | 0 | 31.59881182 | 15.79940591 | 7.371038752 |
| homeostatic | 9dpa | 217.9896355 | 158.6563413 | 188.3229884 | -0.462224744 |
| homeostatic | 9dpa | 35.80569828 | 12.70897241 | 24.25733535 | -1.500833409 |
| homeostatic | 9dpa | 433.4088073 | 546.6254467 | 490.017127 | 0.33920662 |
| homeostatic | 9dpa | 0 | 29.86988944 | 14.93494472 | 7.2910044 |
| homeostatic | 9dpa | 550.6685497 | 361.3554502 | 456.012 | -0.610545255 |
| homeostatic | 9dpa | 2098.439104 | 2671.085108 | 2384.762106 | 0.347703295 |
| homeostatic | 9dpa | 147.4390576 | 209.066821 | 178.2529393 | 0.505444085 |
| homeostatic | 9dpa | 899.529493 | 646.300047 | 772.91477 | -0.479904347 |
| homeostatic | 9dpa | 49.5822668 | 30.54114944 | 40.06170812 | -0.697034232 |
| homeostatic | 9dpa | 43.30021168 | 263.6100786 | 153.4551451 | 2.604795179 |
| homeostatic | 9dpa | 1151.301419 | 938.6852665 | 1044.993343 | -0.295668224 |
| homeostatic | 9dpa | 99.68194752 | 184.0195159 | 141.8507317 | 0.890471847 |
| homeostatic | 9dpa | 68.92392969 | 45.1162695 | 57.0200996 | -0.624045467 |
| homeostatic | 9dpa | 27.91698523 | 58.41529208 | 43.16613866 | 1.07535142 |
| homeostatic | 9dpa | 463.2391239 | 319.5991953 | 391.4191596 | -0.535529832 |
| homeostatic | 9dpa | 478.8913908 | 860.9774662 | 669.9344285 | 0.847254857 |
| homeostatic | 9dpa | 624.8626741 | 747.9106796 | 686.3866769 | 0.260740203 |
| homeostatic | 9dpa | 9012.909366 | 11505.58802 | 10259.24869 | 0.352502849 |
| homeostatic | 9dpa | 242.8902587 | 120.0860536 | 181.4881562 | -1.016174553 |
| homeostatic | 9dpa | 354.3798668 | 268.4861547 | 311.4330107 | -0.404431659 |
| homeostatic | 9dpa | 32.12062257 | 66.12356026 | 49.12209142 | 1.030467955 |

| | | | | | |
|---|---|---|---|---|---|
| homeostatic | 9dpa | 809.1310485 | 668.9588646 | 739.0449566 | -0.276291027 |
| homeostatic | 9dpa | 14.50095644 | 33.64874644 | 24.07485144 | 1.225317848 |
| homeostatic | 9dpa | 194.6393845 | 245.4828031 | 220.0610938 | 0.339987969 |
| homeostatic | 9dpa | 0 | 30.69025875 | 15.34512937 | 7.330210468 |
| homeostatic | 9dpa | 418.9085878 | 259.0240726 | 338.9663302 | -0.694424015 |
| homeostatic | 9dpa | 6175.004905 | 7356.1478 | 6765.576353 | 0.252882048 |
| homeostatic | 9dpa | 2245.376752 | 1726.409906 | 1985.893329 | -0.379936398 |
| homeostatic | 9dpa | 14.57671384 | 43.85134429 | 29.21402907 | 1.586587554 |
| homeostatic | 9dpa | 2571.113278 | 1709.623169 | 2140.368224 | -0.588306537 |
| homeostatic | 9dpa | 168.2883701 | 115.1544187 | 141.7213944 | -0.548875768 |
| homeostatic | 9dpa | 18.97043121 | 53.49076343 | 36.23059732 | 1.493513637 |
| homeostatic | 9dpa | 50.52812602 | 28.99934774 | 39.76373688 | -0.818140055 |
| homeostatic | 9dpa | 65.49295876 | 117.0141172 | 91.25353801 | 0.836914541 |
| homeostatic | 9dpa | 1797.529065 | 1328.714785 | 1563.121925 | -0.435666858 |
| homeostatic | 9dpa | 148.554362 | 103.953811 | 126.2540865 | -0.530651307 |
| homeostatic | 9dpa | 1092.51575 | 1751.65033 | 1422.08304 | 0.681541823 |
| homeostatic | 9dpa | 278.1853162 | 102.3291806 | 190.2572484 | -1.441794811 |
| homeostatic | 9dpa | 2899.208353 | 3569.190629 | 3234.199491 | 0.300193735 |
| homeostatic | 9dpa | 526.1625637 | 234.0818948 | 380.1222293 | -1.170952483 |
| homeostatic | 9dpa | 625.3833845 | 724.4692045 | 674.9262945 | 0.213445148 |
| homeostatic | 9dpa | 411.8906416 | 346.3944027 | 379.1425222 | -0.251775563 |
| homeostatic | 9dpa | 195.9758791 | 239.7618953 | 217.8688872 | 0.290489578 |
| homeostatic | 9dpa | 13.00818166 | 36.74322011 | 24.87570088 | 1.503245369 |
| homeostatic | 9dpa | 4161.195921 | 5140.507358 | 4650.851639 | 0.304400954 |
| homeostatic | 9dpa | 1408.012303 | 1102.982923 | 1255.497613 | -0.354184252 |
| homeostatic | 9dpa | 381.2800798 | 454.4788373 | 417.8794585 | 0.256992636 |
| homeostatic | 9dpa | 77.96239795 | 129.7733213 | 103.8678596 | 0.744827715 |
| homeostatic | 9dpa | 121.1188121 | 0 | 60.55940605 | -9.451032144 |
| homeostatic | 9dpa | 7.923672825 | 29.83744265 | 18.88055774 | 1.924069807 |
| homeostatic | 9dpa | 18.59496636 | 65.36751939 | 41.98124288 | 1.808395735 |
| homeostatic | 9dpa | 39.88592115 | 74.45886889 | 57.17239502 | 0.906623858 |
| homeostatic | 9dpa | 137.7756637 | 79.12134909 | 108.4485064 | -0.800630406 |
| homeostatic | 9dpa | 2117.159927 | 2601.306517 | 2359.233222 | 0.297642016 |
| homeostatic | 9dpa | 0 | 29.80282381 | 14.90141191 | 7.28708589 |
| homeostatic | 9dpa | 197.4021222 | 143.1604407 | 170.2812815 | -0.468233468 |
| homeostatic | 9dpa | 149.9466241 | 99.51205284 | 124.7293385 | -0.590148772 |
| homeostatic | 9dpa | 272.0367528 | 327.6013997 | 299.8190762 | 0.261029246 |
| homeostatic | 9dpa | 5.028335018 | 68.40430739 | 36.7163212 | 3.762554031 |
| homeostatic | 9dpa | 295.5197668 | 426.2498592 | 360.884813 | 0.530393884 |
| homeostatic | 9dpa | 23.98355658 | 61.7408349 | 42.86219574 | 1.365638975 |
| homeostatic | 9dpa | 986.3338082 | 787.5160856 | 886.9249469 | -0.325098619 |
| homeostatic | 9dpa | 1022.453446 | 1194.383786 | 1108.418616 | 0.226390461 |
| homeostatic | 9dpa | 214.0762973 | 389.3797866 | 301.728042 | 0.864092136 |
| homeostatic | 9dpa | 61.66910786 | 28.42716133 | 45.04813459 | -1.112972621 |
| homeostatic | 9dpa | 172.1204687 | 115.271085 | 143.6957769 | -0.575020933 |

| | | | | | |
|---|---|---|---|---|---|
| homeostatic | 9dpa | 556.9760452 | 475.1151547 | 516.0456 | -0.229295114 |
| homeostatic | 9dpa | 612.6005234 | 445.6959632 | 529.1482433 | -0.461879985 |
| homeostatic | 9dpa | 7854.424904 | 9424.248959 | 8639.336931 | 0.263021536 |
| homeostatic | 9dpa | 154.8279962 | 90.65873033 | 122.7433633 | -0.772071063 |
| homeostatic | 9dpa | 8414.923164 | 10902.04005 | 9658.481607 | 0.373778301 |
| homeostatic | 9dpa | 357.9987002 | 269.1813271 | 313.5900137 | -0.414131148 |
| homeostatic | 9dpa | 4767.717037 | 6264.746237 | 5516.231637 | 0.394011181 |
| homeostatic | 9dpa | 14.63298986 | 65.43323227 | 40.03311107 | 2.156870807 |
| homeostatic | 9dpa | 27.00225812 | 0 | 13.50112906 | -7.285930558 |
| homeostatic | 9dpa | 7.634785776 | 43.17616115 | 25.40547346 | 2.512239636 |
| homeostatic | 9dpa | 9.940509406 | 34.39841972 | 22.16946456 | 1.785491652 |
| homeostatic | 9dpa | 0 | 30.41910187 | 15.20955094 | 7.315821709 |
| homeostatic | 9dpa | 116.6417724 | 0 | 58.32088618 | -9.396640803 |
| homeostatic | 9dpa | 157.6736205 | 218.9032116 | 188.288416 | 0.477622423 |
| homeostatic | 9dpa | 401.3564076 | 338.1025818 | 369.7294947 | -0.247794453 |
| homeostatic | 9dpa | 121.3424985 | 88.75697143 | 105.0497349 | -0.45253957 |
| homeostatic | 9dpa | 414.4600235 | 353.061318 | 383.7606707 | -0.23087008 |
| homeostatic | 9dpa | 637.4306853 | 516.5934152 | 577.0120503 | -0.305251395 |
| homeostatic | 9dpa | 206.172194 | 114.8447483 | 160.5084711 | -0.843958937 |
| homeostatic | 9dpa | 240.0540695 | 186.5909783 | 213.3225239 | -0.367239334 |
| homeostatic | 9dpa | 37.38813243 | 68.68830124 | 53.03821684 | 0.878342267 |
| homeostatic | 9dpa | 154.6667389 | 231.5173909 | 193.0920649 | 0.587864784 |
| homeostatic | 9dpa | 142.5105959 | 219.3457414 | 180.9281687 | 0.623673983 |
| homeostatic | 9dpa | 806.7934108 | 328.4787322 | 567.6360715 | -1.296844732 |
| homeostatic | 9dpa | 4357.408043 | 4954.472106 | 4655.940075 | 0.185745236 |
| homeostatic | 9dpa | 100.1424906 | 70.48016553 | 85.31132805 | -0.509727841 |
| homeostatic | 9dpa | 317.1821963 | 571.9382549 | 444.5602256 | 0.85211149 |
| homeostatic | 9dpa | 18.49393419 | 33.71014382 | 26.102039 | 0.866530689 |
| homeostatic | 9dpa | 1110.253177 | 782.7406739 | 946.4969255 | -0.504366086 |
| homeostatic | 9dpa | 2830.291778 | 2404.773166 | 2617.532472 | -0.235279649 |
| homeostatic | 9dpa | 1142.783472 | 1526.307862 | 1334.545667 | 0.417535605 |
| homeostatic | 9dpa | 217.6619081 | 274.7664369 | 246.2141725 | 0.341084265 |
| homeostatic | 9dpa | 272.2299275 | 401.2380164 | 336.7339719 | 0.561582009 |
| homeostatic | 9dpa | 147.764533 | 98.7048135 | 123.2346732 | -0.58600487 |
| homeostatic | 9dpa | 238.0681478 | 182.2156536 | 210.1419007 | -0.386460352 |
| homeostatic | 9dpa | 103.1197009 | 146.6913273 | 124.9055141 | 0.503021995 |
| homeostatic | 9dpa | 2366.260648 | 2048.375219 | 2207.317934 | -0.208163705 |
| homeostatic | 9dpa | 26.74242688 | 0 | 13.37121344 | -7.271982657 |
| homeostatic | 9dpa | 2567.066653 | 2968.575886 | 2767.821269 | 0.21086947 |
| homeostatic | 9dpa | 769.3772292 | 885.3369755 | 827.3571023 | 0.205569516 |
| homeostatic | 9dpa | 21760.35456 | 15149.40102 | 18454.87779 | -0.522370641 |
| homeostatic | 9dpa | 222.0936467 | 353.8786555 | 287.9861511 | 0.673331305 |
| homeostatic | 9dpa | 31.9912273 | 51.33020143 | 41.66071436 | 0.687109682 |
| homeostatic | 9dpa | 49.33089995 | 80.21517424 | 64.7730371 | 0.696848898 |
| homeostatic | 9dpa | 78.05907527 | 53.27944507 | 65.66926017 | -0.543364184 |

| | | | | | |
|---|---|---|---|---|---|
| homeostatic | 9dpa | 1020.365378 | 667.2794499 | 843.8224139 | -0.614311668 |
| homeostatic | 9dpa | 670.2610631 | 533.0616846 | 601.6613739 | -0.333112724 |
| homeostatic | 9dpa | 298.6954805 | 432.85472 | 365.7751002 | 0.535955791 |
| homeostatic | 9dpa | 96.35265443 | 261.9809807 | 179.1668175 | 1.445759368 |
| homeostatic | 9dpa | 358.2022442 | 466.3605568 | 412.2814005 | 0.379654444 |
| homeostatic | 9dpa | 70.3073913 | 21.8946612 | 46.10102625 | -1.675959011 |
| homeostatic | 9dpa | 439.7503218 | 369.0549932 | 404.4026575 | -0.254178105 |
| homeostatic | 9dpa | 3633.1401 | 2879.643912 | 3256.392006 | -0.334916706 |
| homeostatic | 9dpa | 212.3853484 | 152.0286901 | 182.2070193 | -0.488110664 |
| homeostatic | 9dpa | 6209.09383 | 7398.340183 | 6803.717006 | 0.253074776 |
| homeostatic | 9dpa | 29.5819962 | 3.522322152 | 16.55215918 | -3.054864259 |
| homeostatic | 9dpa | 998.2001312 | 1249.907599 | 1124.053865 | 0.325262449 |
| homeostatic | 9dpa | 361.4753293 | 211.4722157 | 286.4737725 | -0.775400136 |
| homeostatic | 9dpa | 98.95224282 | 61.79235885 | 80.37230084 | -0.677331202 |
| homeostatic | 9dpa | 168.9592114 | 125.8239677 | 147.3915896 | -0.435532263 |
| homeostatic | 9dpa | 189.8494353 | 250.2862517 | 220.0678435 | 0.398845289 |
| homeostatic | 9dpa | 121.4242917 | 65.71026957 | 93.56728066 | -0.888039733 |
| homeostatic | 9dpa | 21.66593465 | 66.83152214 | 44.24872839 | 1.620193953 |
| homeostatic | 9dpa | 911.4839181 | 1083.700988 | 997.5924528 | 0.248655215 |
| homeostatic | 9dpa | 306.8378357 | 361.3471603 | 334.092498 | 0.239342865 |
| homeostatic | 9dpa | 113.2245468 | 79.7955365 | 96.51004164 | -0.518036426 |
| homeostatic | 9dpa | 2543.783869 | 1324.906599 | 1934.345234 | -0.940551062 |
| homeostatic | 9dpa | 24.17631871 | 57.42801472 | 40.80216672 | 1.242990451 |
| homeostatic | 9dpa | 163.8961858 | 358.4179381 | 261.1570619 | 1.129294156 |
| homeostatic | 9dpa | 34.53741331 | 99.50496061 | 67.02118696 | 1.529522995 |
| homeostatic | 9dpa | 129.7019013 | 84.77555848 | 107.2387299 | -0.617174995 |
| homeostatic | 9dpa | 58.36160134 | 33.28988269 | 45.82574201 | -0.814158808 |
| homeostatic | 9dpa | 294.1381217 | 499.6744664 | 396.9062941 | 0.762180148 |
| homeostatic | 9dpa | 295.2444692 | 405.69998 | 350.4722246 | 0.462669279 |
| homeostatic | 9dpa | 1017.860335 | 644.8127295 | 831.3365321 | -0.659074933 |
| homeostatic | 9dpa | 85.06989996 | 9.196247974 | 47.13307397 | -3.201596689 |
| homeostatic | 9dpa | 408.8578726 | 90.00969778 | 249.4337852 | -2.182130359 |
| homeostatic | 9dpa | 343.9442459 | 491.7919956 | 417.8681208 | 0.516745872 |
| homeostatic | 9dpa | 232.8182296 | 331.3963214 | 282.1072755 | 0.506878841 |
| homeostatic | 9dpa | 335.8526921 | 445.2592369 | 390.5559645 | 0.409707249 |
| homeostatic | 9dpa | 12.82500579 | 36.16388428 | 24.49444503 | 1.505590679 |
| homeostatic | 9dpa | 675.3521353 | 832.0913054 | 753.7217203 | 0.303664509 |
| homeostatic | 9dpa | 10029.66647 | 12448.85688 | 11239.26168 | 0.311916188 |
| homeostatic | 9dpa | 781.7312871 | 994.1432875 | 887.9372873 | 0.346064318 |
| homeostatic | 9dpa | 9547.806243 | 11387.25405 | 10467.53015 | 0.25443277 |
| homeostatic | 9dpa | 971.1740799 | 1154.16996 | 1062.67202 | 0.252173549 |
| homeostatic | 9dpa | 759.4221977 | 1196.217859 | 977.8200282 | 0.654897873 |
| homeostatic | 9dpa | 156.5588211 | 204.3758331 | 180.4673271 | 0.380324717 |
| homeostatic | 9dpa | 264.2289241 | 183.9543382 | 224.0916311 | -0.521524912 |
| homeostatic | 9dpa | 42.51376257 | 12.51025202 | 27.5120073 | -1.761594362 |

| | | | | | |
|---|---|---|---|---|---|
| homeostatic | 9dpa | 306.074923 | 175.0116846 | 240.5433038 | -0.80139282 |
| homeostatic | 9dpa | 83.61369964 | 221.2494507 | 152.4315752 | 1.405511367 |
| homeostatic | 9dpa | 110.662203 | 54.73501515 | 82.69860909 | -1.016063056 |
| homeostatic | 9dpa | 0 | 28.86005525 | 14.43002762 | 7.241198105 |
| homeostatic | 9dpa | 12.63625293 | 41.24601481 | 26.94113387 | 1.710263587 |
| homeostatic | 9dpa | 0 | 27.01364452 | 13.50682226 | 7.146653367 |
| homeostatic | 9dpa | 113.2863348 | 59.96006915 | 86.62320197 | -0.919848092 |
| homeostatic | 9dpa | 107.4398273 | 0 | 53.71991366 | -9.278183032 |
| homeostatic | 9dpa | 25.77588935 | 78.2887859 | 52.03233762 | 1.613559273 |
| homeostatic | 9dpa | 3.886853576 | 46.23732662 | 25.0620901 | 3.571536634 |
| homeostatic | 9dpa | 304.5065762 | 363.1707963 | 333.8386862 | 0.254093001 |
| homeostatic | 9dpa | 1958.184301 | 2327.261841 | 2142.723071 | 0.250227095 |
| homeostatic | 9dpa | 294.8023301 | 225.876722 | 260.3395261 | -0.386679282 |
| homeostatic | 9dpa | 140.3363225 | 211.2845082 | 175.8104153 | 0.583146689 |
| homeostatic | 9dpa | 532.9271855 | 358.9639352 | 445.9455603 | -0.571350843 |
| homeostatic | 9dpa | 550.1187736 | 776.3072435 | 663.2130085 | 0.498746648 |
| homeostatic | 9dpa | 623.3432626 | 508.2272546 | 565.7852586 | -0.299694701 |
| homeostatic | 9dpa | 1.818818723 | 32.95853671 | 17.38867772 | 4.179059335 |
| homeostatic | 9dpa | 331.3539468 | 913.9969887 | 622.6754677 | 1.463572599 |
| homeostatic | 9dpa | 65.05954363 | 17.65616115 | 41.35785239 | -1.878577465 |
| homeostatic | 9dpa | 68.65589757 | 120.2536514 | 94.45477447 | 0.81177507 |
| homeostatic | 9dpa | 15.23020812 | 38.84531696 | 27.03776254 | 1.342485396 |
| homeostatic | 9dpa | 31.23874849 | 12.28484941 | 21.76179895 | -1.311557372 |
| homeostatic | 9dpa | 146.0593737 | 85.42649737 | 115.7429356 | -0.78611244 |
| homeostatic | 9dpa | 322.374994 | 250.1851289 | 286.2800614 | -0.363884697 |
| homeostatic | 9dpa | 43.38553762 | 24.06508798 | 33.7253128 | -0.835412128 |
| homeostatic | 9dpa | 48.1270503 | 19.18575658 | 33.65640344 | -1.328066639 |
| homeostatic | 9dpa | 143.8151727 | 100.2597364 | 122.0374545 | -0.524314587 |
| homeostatic | 9dpa | 495.3458276 | 381.1768079 | 438.2613178 | -0.382807467 |
| homeostatic | 9dpa | 26.06331223 | 0 | 13.03165612 | -7.235044151 |
| homeostatic | 9dpa | 49.99994688 | 3.896281704 | 26.94811429 | -3.679036812 |
| homeostatic | 9dpa | 65.44952542 | 105.4064988 | 85.42801211 | 0.690599511 |
| homeostatic | 9dpa | 379.978178 | 554.1014684 | 467.0398232 | 0.543040399 |
| homeostatic | 9dpa | 1.803993399 | 30.77673356 | 16.29036348 | 4.042328798 |
| homeostatic | 9dpa | 1.803993399 | 30.77673356 | 16.29036348 | 4.042328798 |
| homeostatic | 9dpa | 1.803993399 | 30.77673356 | 16.29036348 | 4.042328798 |
| homeostatic | 9dpa | 1.803993399 | 30.77673356 | 16.29036348 | 4.042328798 |
| homeostatic | 9dpa | 417.3370815 | 530.6608976 | 473.9989895 | 0.347814584 |
| homeostatic | 9dpa | 69.80242374 | 145.5651275 | 107.6837756 | 1.059300218 |
| homeostatic | 9dpa | 1700.872016 | 1434.979559 | 1567.925787 | -0.245713783 |
| homeostatic | 9dpa | 269.7453448 | 123.4530171 | 196.599181 | -1.127178848 |
| homeostatic | 9dpa | 6370.408906 | 7229.340344 | 6799.874625 | 0.183020003 |
| homeostatic | 9dpa | 33.29324314 | 11.36922448 | 22.33123381 | -1.529404792 |
| homeostatic | 9dpa | 725.0660799 | 543.3822494 | 634.2241646 | -0.419335957 |
| homeostatic | 9dpa | 68.67657211 | 29.28828977 | 48.98243094 | -1.244509018 |

| | | | | | |
|---|---|---|---|---|---|
| homeostatic | 9dpa | 53.87083764 | 20.30647996 | 37.0886588 | -1.409831082 |
| homeostatic | 9dpa | 70.9755781 | 8.378997001 | 39.67728755 | -3.085775778 |
| homeostatic | 9dpa | 76.9692795 | 25.20870668 | 51.08899309 | -1.611153554 |
| homeostatic | 9dpa | 450.7566629 | 376.4491389 | 413.6029009 | -0.262405645 |
| homeostatic | 9dpa | 641.8593075 | 890.0714514 | 765.9653794 | 0.473551889 |
| homeostatic | 9dpa | 735.5116969 | 882.5971808 | 809.0544389 | 0.261675877 |
| homeostatic | 9dpa | 170.1260458 | 15.60388061 | 92.86496323 | -3.44675802 |
| homeostatic | 9dpa | 0 | 27.57336888 | 13.78668444 | 7.176311866 |
| homeostatic | 9dpa | 316.7041372 | 383.5561579 | 350.1301476 | 0.282236555 |
| homeostatic | 9dpa | 232.1176138 | 186.3614197 | 209.2395168 | -0.319587057 |
| homeostatic | 9dpa | 4189.022966 | 2449.479095 | 3319.251031 | -0.774284931 |
| homeostatic | 9dpa | 267.4886728 | 403.7718568 | 335.6302648 | 0.593628018 |
| homeostatic | 9dpa | 105.7902938 | 156.8899009 | 131.3400973 | 0.57611975 |
| homeostatic | 9dpa | 67.61862217 | 39.13508437 | 53.37685327 | -0.791643229 |
| homeostatic | 9dpa | 0 | 28.6411515 | 14.32057575 | 7.229031687 |
| homeostatic | 9dpa | 102.7354079 | 62.81058558 | 82.77299674 | -0.714860684 |
| homeostatic | 9dpa | 27.49480066 | 0 | 13.74740033 | -7.312242434 |
| homeostatic | 9dpa | 177.2267918 | 117.9600113 | 147.5934015 | -0.582517733 |
| homeostatic | 9dpa | 26.02429874 | 0 | 13.01214937 | -7.232701775 |
| homeostatic | 9dpa | 820.8647138 | 539.6547929 | 680.2597533 | -0.607622318 |
| homeostatic | 9dpa | 7.015443647 | 162.6850657 | 84.85025469 | 4.535195589 |
| homeostatic | 9dpa | 7.015443647 | 162.6850657 | 84.85025469 | 4.535195589 |
| homeostatic | 9dpa | 103.9590249 | 0 | 51.97951245 | -9.230675959 |
| homeostatic | 9dpa | 443.6416887 | 534.3934037 | 489.0175462 | 0.272094449 |
| homeostatic | 9dpa | 1189.883447 | 1020.266268 | 1105.074858 | -0.220002961 |
| homeostatic | 9dpa | 3176.515942 | 3971.283184 | 3573.899563 | 0.322618637 |
| homeostatic | 9dpa | 73.02831464 | 34.3269707 | 53.67764267 | -1.088225524 |
| homeostatic | 9dpa | 28.73817457 | 55.66508036 | 42.20162747 | 0.94919749 |
| homeostatic | 9dpa | 104.0512881 | 73.94317563 | 88.99723186 | -0.495348385 |
| homeostatic | 9dpa | 26.44920358 | 0 | 13.22460179 | -7.256370643 |
| homeostatic | 9dpa | 687.7559393 | 937.7662407 | 812.76109 | 0.4498908 |
| homeostatic | 9dpa | 370.683363 | 466.5775644 | 418.6304637 | 0.330927978 |
| homeostatic | 9dpa | 33.97333984 | 12.17713998 | 23.07523991 | -1.459304149 |
| homeostatic | 9dpa | 500.7674164 | 325.8861319 | 413.3267742 | -0.620435747 |
| homeostatic | 9dpa | 1350.209186 | 1163.598054 | 1256.90362 | -0.215990797 |
| homeostatic | 9dpa | 114.0765677 | 56.21467882 | 85.14562328 | -1.007305069 |
| homeostatic | 9dpa | 399.772691 | 520.324196 | 460.0484435 | 0.384931941 |
| homeostatic | 9dpa | 61.11436592 | 18.57321407 | 39.84379 | -1.711960881 |
| homeostatic | 9dpa | 103.6414721 | 170.3522529 | 136.9968625 | 0.724453849 |
| homeostatic | 9dpa | 6.841122199 | 123.5772529 | 65.20918755 | 4.17033217 |
| homeostatic | 9dpa | 175.0517562 | 305.8667032 | 240.4592297 | 0.80914567 |
| homeostatic | 9dpa | 319.0884003 | 417.4264567 | 368.2574285 | 0.38482478 |
| homeostatic | 9dpa | 10.63119537 | 41.24707159 | 25.93913348 | 1.96850599 |
| homeostatic | 9dpa | 1563.933433 | 974.9911384 | 1269.462286 | -0.681045583 |
| homeostatic | 9dpa | 140.3833852 | 73.30277727 | 106.8430812 | -0.936055832 |

| | | | | | |
|---|---|---|---|---|---|
| homeostatic | 9dpa | 0 | 119.4648525 | 59.73242624 | 9.290093856 |
| homeostatic | 9dpa | 0 | 119.4648525 | 59.73242624 | 9.290093856 |
| homeostatic | 9dpa | 41.92656352 | 18.51537443 | 30.22096898 | -1.163305752 |
| homeostatic | 9dpa | 652.1802873 | 952.7692961 | 802.4747917 | 0.546189197 |
| homeostatic | 9dpa | 92.21859538 | 52.19420097 | 72.20639818 | -0.818244396 |
| homeostatic | 9dpa | 18.6463141 | 42.93535639 | 30.79083525 | 1.186768219 |
| homeostatic | 9dpa | 324.4528976 | 261.9342751 | 293.1935864 | -0.307868104 |
| homeostatic | 9dpa | 36.68197001 | 74.86243202 | 55.77220101 | 1.026258061 |
| homeostatic | 9dpa | 91.07508008 | 50.15838991 | 70.61673499 | -0.870091583 |
| homeostatic | 9dpa | 63.35752194 | 139.3544564 | 101.3559892 | 1.136859456 |
| homeostatic | 9dpa | 1222.476217 | 995.4369937 | 1108.956605 | -0.297151186 |
| homeostatic | 9dpa | 81.57270686 | 34.98874008 | 58.28072347 | -1.224407603 |
| homeostatic | 9dpa | 69.72781642 | 136.0940043 | 102.9109104 | 0.958953823 |
| homeostatic | 9dpa | 219.209308 | 288.2657252 | 253.7375166 | 0.390243461 |
| homeostatic | 9dpa | 89.18009469 | 375.044578 | 232.1123364 | 2.0731658 |
| homeostatic | 9dpa | 66.8831455 | 40.42841316 | 53.65577933 | -0.739258513 |
| homeostatic | 9dpa | 472.895428 | 555.3121023 | 514.1037652 | 0.233491911 |
| homeostatic | 9dpa | 125.9234968 | 76.59835001 | 101.2609234 | -0.719786385 |
| homeostatic | 9dpa | 29.01393683 | 11.49471324 | 20.25432503 | -1.375908101 |
| homeostatic | 9dpa | 1185.8908 | 1626.647108 | 1406.268954 | 0.456984792 |
| homeostatic | 9dpa | 114733.0439 | 143594.7481 | 129163.896 | 0.323742485 |
| homeostatic | 9dpa | 3086.919696 | 2477.313918 | 2782.116807 | -0.3173715 |
| homeostatic | 9dpa | 162.2669368 | 84.14739299 | 123.2071649 | -0.948255757 |
| homeostatic | 9dpa | 728.2216182 | 867.1381413 | 797.6798797 | 0.252322476 |
| homeostatic | 9dpa | 55.9071271 | 147.0007994 | 101.4539632 | 1.393930872 |
| homeostatic | 9dpa | 219.1632803 | 353.6204767 | 286.3918785 | 0.691610478 |
| homeostatic | 9dpa | 462.6949368 | 310.0617797 | 386.3783582 | -0.573874763 |
| homeostatic | 9dpa | 37.61604826 | 61.64952264 | 49.63278545 | 0.698740524 |
| homeostatic | 9dpa | 0 | 121.4588994 | 60.7294497 | 9.313934096 |
| homeostatic | 9dpa | 691.6398697 | 868.3300882 | 779.9849789 | 0.325837566 |
| homeostatic | 9dpa | 1073.927718 | 1459.760614 | 1266.844166 | 0.442605166 |
| homeostatic | 9dpa | 67.33502323 | 40.21025376 | 53.77263849 | -0.762847892 |
| homeostatic | 9dpa | 12393.89325 | 15586.45891 | 13990.17608 | 0.330862504 |
| homeostatic | 9dpa | 32.63589059 | 96.33498583 | 64.48543821 | 1.556946557 |
| homeostatic | 9dpa | 421.8215584 | 542.3049711 | 482.0632648 | 0.366158746 |
| homeostatic | 9dpa | 653.6531678 | 563.5687762 | 608.610972 | -0.211044095 |
| homeostatic | 9dpa | 694.5068222 | 848.8595026 | 771.6831624 | 0.290579601 |
| homeostatic | 9dpa | 36227.37936 | 42513.67713 | 39370.52824 | 0.230916134 |
| homeostatic | 9dpa | 1628.50084 | 1118.533442 | 1373.517141 | -0.541483085 |
| homeostatic | 9dpa | 72.72073434 | 36.4658645 | 54.59329942 | -0.986175649 |
| homeostatic | 9dpa | 366.2324442 | 149.0864714 | 257.6594578 | -1.296975906 |
| homeostatic | 9dpa | 1562.531531 | 1146.961453 | 1354.746492 | -0.446177948 |
| homeostatic | 9dpa | 0 | 115.5072325 | 57.75361626 | 9.241499223 |
| homeostatic | 9dpa | 92.6021751 | 51.33264972 | 71.96741241 | -0.857433462 |
| homeostatic | 9dpa | 223.0392316 | 170.5039584 | 196.771595 | -0.39267252 |

| | | | | | |
|---|---|---|---|---|---|
| homeostatic | 9dpa | 2695.023199 | 3279.063874 | 2987.043536 | 0.283367945 |
| homeostatic | 9dpa | 175.3272455 | 366.9662661 | 271.1467558 | 1.063329975 |
| homeostatic | 9dpa | 22.07110643 | 63.54318041 | 42.80714342 | 1.524163636 |
| homeostatic | 9dpa | 285.5194811 | 112.8058112 | 199.1626462 | -1.344773555 |
| homeostatic | 9dpa | 250.2519114 | 365.9954352 | 308.1236733 | 0.552762253 |
| homeostatic | 9dpa | 292.4896715 | 445.5997149 | 369.0446932 | 0.60817294 |
| homeostatic | 9dpa | 0 | 117.9373227 | 58.96866134 | 9.271586633 |
| homeostatic | 9dpa | 0 | 30.79705144 | 15.39852572 | 7.333193921 |
| homeostatic | 9dpa | 410.3919851 | 827.256849 | 618.8244171 | 1.01217601 |
| homeostatic | 9dpa | 135.4513134 | 19.00761489 | 77.22946417 | -2.837648307 |
| homeostatic | 9dpa | 828.7772202 | 676.4405193 | 752.6088698 | -0.29505665 |
| homeostatic | 9dpa | 470.4317331 | 366.804857 | 418.618295 | -0.356095431 |
| homeostatic | 9dpa | 1432.286055 | 2008.37827 | 1720.332163 | 0.488064769 |
| homeostatic | 9dpa | 129.0467041 | 198.5200918 | 163.7833979 | 0.623381155 |
| homeostatic | 9dpa | 71.65456486 | 26.86481628 | 49.25969057 | -1.420717428 |
| homeostatic | 9dpa | 409.5166863 | 505.1365057 | 457.326596 | 0.303599231 |
| homeostatic | 9dpa | 1.818818723 | 31.29528492 | 16.55705182 | 4.105457292 |
| homeostatic | 9dpa | 127.4862399 | 186.636445 | 157.0613425 | 0.556987256 |
| homeostatic | 9dpa | 0 | 27.21648266 | 13.60824133 | 7.155709092 |
| homeostatic | 9dpa | 254.0411057 | 297.4006018 | 275.7208537 | 0.229891927 |
| homeostatic | 9dpa | 388.0965917 | 295.695662 | 341.8961268 | -0.396501122 |
| homeostatic | 9dpa | 239.1181888 | 385.3929765 | 312.2555826 | 0.68761785 |
| homeostatic | 9dpa | 283.4862769 | 20.62472308 | 152.0555 | -3.777683534 |
| homeostatic | 9dpa | 240.6985759 | 150.9181348 | 195.8083553 | -0.67776363 |
| homeostatic | 9dpa | 2353.618002 | 2709.415388 | 2531.516695 | 0.203446542 |
| homeostatic | 9dpa | 214.9991399 | 486.7580808 | 350.8786104 | 1.177243378 |
| homeostatic | 9dpa | 979.8926368 | 826.6777281 | 903.2851825 | -0.246879253 |
| homeostatic | 9dpa | 307.9598563 | 180.8500745 | 244.4049654 | -0.773598839 |
| homeostatic | 9dpa | 25.79276561 | 0 | 12.8963828 | -7.219583197 |
| homeostatic | 9dpa | 34.85080519 | 95.16335294 | 65.00707907 | 1.442230833 |
| homeostatic | 9dpa | 195.5078937 | 246.8263254 | 221.1671095 | 0.335646883 |
| homeostatic | 9dpa | 0 | 26.50621959 | 13.25310979 | 7.118099913 |
| homeostatic | 9dpa | 176.5535222 | 112.7247432 | 144.6391327 | -0.647620485 |
| homeostatic | 9dpa | 252.4873989 | 297.6297299 | 275.0585644 | 0.239154757 |
| homeostatic | 9dpa | 159.3068802 | 233.0449641 | 196.1759222 | 0.543088682 |
| homeostatic | 9dpa | 62.83754189 | 11.75266378 | 37.29510284 | -2.433507839 |
| homeostatic | 9dpa | 449.5678037 | 606.0184237 | 527.7931137 | 0.433322616 |
| homeostatic | 9dpa | 59.54675862 | 37.90880619 | 48.72778241 | -0.653227531 |
| homeostatic | 9dpa | 8455.705946 | 9840.28823 | 9147.997088 | 0.218802616 |
| homeostatic | 9dpa | 911.876073 | 1085.02668 | 998.4513766 | 0.252847441 |
| homeostatic | 9dpa | 488.5761333 | 595.7853983 | 542.1807658 | 0.289194995 |
| homeostatic | 9dpa | 0 | 28.03215585 | 14.01607792 | 7.197889026 |
| homeostatic | 9dpa | 0 | 26.41173492 | 13.20586746 | 7.113288342 |
| homeostatic | 9dpa | 696.5592643 | 887.1381269 | 791.8486956 | 0.34888805 |
| homeostatic | 9dpa | 682.7870431 | 591.9355592 | 637.3613012 | -0.210095295 |

| | | | | | |
|---|---|---|---|---|---|
| homeostatic | 9dpa | 34.034598 | 6.17798612 | 20.10629206 | -2.472020687 |
| homeostatic | 9dpa | 101.0900077 | 0 | 50.54500386 | -9.190183337 |
| homeostatic | 9dpa | 0 | 28.73619324 | 14.36809662 | 7.233961423 |
| homeostatic | 9dpa | 1351.796717 | 1555.984462 | 1453.890589 | 0.20133825 |
| homeostatic | 9dpa | 23218.52502 | 18437.88933 | 20828.20718 | -0.33266232 |
| homeostatic | 9dpa | 42.22088485 | 19.90376333 | 31.06232409 | -1.097834007 |
| homeostatic | 9dpa | 496.3691796 | 406.3663621 | 451.3677708 | -0.293411759 |
| homeostatic | 9dpa | 442.4531314 | 170.2389808 | 306.3460561 | -1.376353701 |
| homeostatic | 9dpa | 1100.597381 | 693.242884 | 896.9201323 | -0.668364124 |
| homeostatic | 9dpa | 271.8166234 | 207.6630691 | 239.7398462 | -0.394553073 |
| homeostatic | 9dpa | 53.28203125 | 376.34343 | 214.8127306 | 2.821101426 |
| homeostatic | 9dpa | 489.6044431 | 772.2566774 | 630.9305602 | 0.657475461 |
| homeostatic | 9dpa | 189.8549764 | 343.1688408 | 266.5119086 | 0.851811533 |
| homeostatic | 9dpa | 248.5309788 | 396.4136415 | 322.4723102 | 0.675570779 |
| homeostatic | 9dpa | 134.4428174 | 30.23756908 | 82.34019326 | -2.151468982 |
| homeostatic | 9dpa | 103.6394238 | 0 | 51.81971192 | -9.22611582 |
| homeostatic | 9dpa | 131.8633159 | 23.28998264 | 77.57664927 | -2.497346533 |
| homeostatic | 9dpa | 0 | 113.201 | 56.6005 | 9.21251354 |
| homeostatic | 9dpa | 180.8513053 | 232.5070787 | 206.679192 | 0.367087618 |
| homeostatic | 9dpa | 141.7199811 | 222.8323806 | 182.2761808 | 0.6586829 |
| homeostatic | 9dpa | 1199.326811 | 813.1763501 | 1006.251581 | -0.560005832 |
| homeostatic | 9dpa | 16.02565147 | 33.2602121 | 24.64293178 | 1.046802176 |
| homeostatic | 9dpa | 89.01699108 | 56.00817828 | 72.51258468 | -0.685869417 |
| homeostatic | 9dpa | 170.1180795 | 126.335058 | 148.2265688 | -0.428594092 |
| homeostatic | 9dpa | 5.444063692 | 101.1322126 | 53.28813814 | 4.208869596 |
| homeostatic | 9dpa | 342.0473527 | 255.2212721 | 298.6343124 | -0.427376131 |
| homeostatic | 9dpa | 74.06620061 | 110.4082425 | 92.23722154 | 0.58808109 |
| homeostatic | 9dpa | 121.1734357 | 46.44654375 | 83.80998974 | -1.379908177 |
| homeostatic | 9dpa | 38.89929209 | 75.74215368 | 57.32072289 | 0.971100503 |
| homeostatic | 9dpa | 191.3857446 | 130.125379 | 160.7555618 | -0.561217016 |
| homeostatic | 9dpa | 300.151512 | 371.4584648 | 335.8049884 | 0.305401032 |
| homeostatic | 9dpa | 986.0130049 | 726.4292792 | 856.221142 | -0.443151138 |
| homeostatic | 9dpa | 115.8375614 | 202.5920758 | 159.2148186 | 0.807532566 |
| homeostatic | 9dpa | 16.98146597 | 33.5224026 | 25.25193428 | 0.978898543 |
| homeostatic | 9dpa | 200.6118295 | 8.348329577 | 104.4800795 | -4.567373383 |
| homeostatic | 9dpa | 6.186811117 | 41.01260486 | 23.59970799 | 2.729422373 |
| homeostatic | 9dpa | 146.1799317 | 219.9277267 | 183.0538292 | 0.588557356 |
| homeostatic | 9dpa | 0 | 26.39471066 | 13.19735533 | 7.111790548 |
| homeostatic | 9dpa | 704.6827092 | 382.9519697 | 543.8173394 | -0.881807491 |
| homeostatic | 9dpa | 331.8628918 | 147.7402879 | 239.8015898 | -1.164103283 |
| homeostatic | 9dpa | 636.5415573 | 795.9681327 | 716.254845 | 0.322688095 |
| homeostatic | 9dpa | 143.9425549 | 243.6659223 | 193.8042386 | 0.75647289 |
| homeostatic | 9dpa | 7830.506409 | 5986.523448 | 6908.514928 | -0.387171637 |
| homeostatic | 9dpa | 190.5842259 | 144.9040021 | 167.744114 | -0.399291979 |
| homeostatic | 9dpa | 233.7062024 | 345.8654534 | 289.7858279 | 0.561571012 |

| | | | | | |
|---|---|---|---|---|---|
| homeostatic | 9dpa | 40.34123715 | 84.50702922 | 62.42413319 | 1.068445291 |
| homeostatic | 9dpa | 36.25485669 | 19.30292481 | 27.77889075 | -0.920448896 |
| homeostatic | 9dpa | 7.28659937 | 40.37647206 | 23.83153571 | 2.457302148 |
| homeostatic | 9dpa | 98.56184958 | 0 | 49.28092479 | -9.153558153 |
| homeostatic | 9dpa | 94.93955063 | 41.30282109 | 68.12118586 | -1.193503568 |
| homeostatic | 9dpa | 377.3680596 | 741.9632426 | 559.6656511 | 0.976009228 |
| homeostatic | 9dpa | 30.37310613 | 52.42378259 | 41.39844436 | 0.778354103 |
| homeostatic | 9dpa | 888.0303117 | 1088.681123 | 988.3557175 | 0.29511495 |
| homeostatic | 9dpa | 23.86254121 | 50.15338141 | 37.00796131 | 1.073847758 |
| homeostatic | 9dpa | 497.9293495 | 376.5033403 | 437.2163449 | -0.405775509 |
| homeostatic | 9dpa | 0 | 25.78450995 | 12.89225498 | 7.078924083 |
| homeostatic | 9dpa | 4054.322295 | 2788.468168 | 3421.395231 | -0.539670153 |
| homeostatic | 9dpa | 127.4902097 | 179.0833175 | 153.2867636 | 0.491643196 |
| homeostatic | 9dpa | 13.72261042 | 86.76190108 | 50.24225575 | 2.649958898 |
| homeostatic | 9dpa | 45.1532349 | 76.21154678 | 60.68239084 | 0.755982563 |
| homeostatic | 9dpa | 11.75867264 | 39.1481428 | 25.45340772 | 1.72615551 |
| homeostatic | 9dpa | 305.6083013 | 209.1645473 | 257.3864243 | -0.546093941 |
| homeostatic | 9dpa | 37.75793387 | 13.39598555 | 25.57695971 | -1.519045983 |
| homeostatic | 9dpa | 0 | 110.5186756 | 55.25933781 | 9.177730198 |
| homeostatic | 9dpa | 956.4152699 | 1137.852006 | 1047.133638 | 0.251910749 |
| homeostatic | 9dpa | 180.0610336 | 120.510342 | 150.2856878 | -0.589289575 |
| homeostatic | 9dpa | 1067.293581 | 856.344231 | 961.818906 | -0.316620407 |
| homeostatic | 9dpa | 673.4442134 | 774.2947194 | 723.8694664 | 0.202380952 |
| homeostatic | 9dpa | 104.348577 | 135.0600447 | 119.7043108 | 0.367504145 |
| homeostatic | 9dpa | 38.96644239 | 17.75770428 | 28.36207333 | -1.146859672 |
| homeostatic | 9dpa | 145.9971922 | 208.3629224 | 177.1800573 | 0.522290311 |
| homeostatic | 9dpa | 522.8692021 | 704.0267435 | 613.4479728 | 0.431687144 |
| homeostatic | 9dpa | 80.68508576 | 38.40612334 | 59.54560455 | -1.067538106 |
| homeostatic | 9dpa | 188.6691199 | 233.1649606 | 210.9170402 | 0.305216183 |
| homeostatic | 9dpa | 89.01643674 | 40.8655008 | 64.94096877 | -1.127290112 |
| homeostatic | 9dpa | 328.7523191 | 424.0742412 | 376.4132802 | 0.365639886 |
| homeostatic | 9dpa | 676.6503003 | 781.1233824 | 728.8868413 | 0.208321996 |
| homeostatic | 9dpa | 881.3865167 | 546.0066225 | 713.6965696 | -0.691434277 |
| homeostatic | 9dpa | 123.7312154 | 63.53816869 | 93.63469204 | -0.96475661 |
| homeostatic | 9dpa | 190.0999272 | 123.8263823 | 156.9631547 | -0.618562912 |
| homeostatic | 9dpa | 32.78497536 | 5.61176826 | 19.19837181 | -2.507371698 |
| homeostatic | 9dpa | 27.4835407 | 320.3686403 | 173.9260905 | 3.542478971 |
| homeostatic | 9dpa | 30.241278 | 16.36245821 | 23.30186811 | -0.887410746 |
| homeostatic | 9dpa | 2801.945202 | 2495.912625 | 2648.928913 | -0.166314236 |
| homeostatic | 9dpa | 37.336526 | 18.01267252 | 27.67459926 | -1.07331149 |
| homeostatic | 9dpa | 774.4788555 | 1039.511964 | 906.99541 | 0.425754577 |
| homeostatic | 9dpa | 367.5436289 | 453.5441909 | 410.5439099 | 0.300467808 |
| homeostatic | 9dpa | 75.36373555 | 133.059167 | 104.2114513 | 0.819414362 |
| homeostatic | 9dpa | 24.75249102 | 0 | 12.37624551 | -7.16004323 |
| homeostatic | 9dpa | 474.5220861 | 784.3737443 | 629.4479152 | 0.725689233 |

| | | | | | |
|---|---|---|---|---|---|
| homeostatic | 9dpa | 980.4926014 | 840.5083734 | 910.5004874 | -0.22524609 |
| homeostatic | 9dpa | 267.3137814 | 216.3189599 | 241.8163706 | -0.30847762 |
| homeostatic | 9dpa | 37.49653296 | 11.27287883 | 24.3847059 | -1.741226562 |
| homeostatic | 9dpa | 605.3943419 | 800.162999 | 702.7786705 | 0.401362989 |
| homeostatic | 9dpa | 71.82832238 | 49.1452857 | 60.48680404 | -0.540068916 |
| homeostatic | 9dpa | 602.2556004 | 1346.545043 | 974.4003215 | 1.160994025 |
| homeostatic | 9dpa | 59.31725452 | 85.81634102 | 72.56679777 | 0.534431694 |
| homeostatic | 9dpa | 196.9253747 | 131.9803725 | 164.4528736 | -0.587555553 |
| homeostatic | 9dpa | 4628.773025 | 5776.620809 | 5202.696917 | 0.319872519 |
| homeostatic | 9dpa | 1389.0945 | 1771.26329 | 1580.178895 | 0.351464081 |
| homeostatic | 9dpa | 99.94911584 | 0 | 49.97455792 | -9.173811588 |
| homeostatic | 9dpa | 65.41938931 | 90.27144617 | 77.84541774 | 0.47088414 |
| homeostatic | 9dpa | 164.886847 | 236.1418763 | 200.5143617 | 0.516807973 |
| homeostatic | 9dpa | 0 | 25.12276547 | 12.56138273 | 7.04148018 |
| homeostatic | 9dpa | 58.29363795 | 309.5331328 | 183.9133854 | 2.409664731 |
| homeostatic | 9dpa | 795.741695 | 997.9462214 | 896.8439582 | 0.326802419 |
| homeostatic | 9dpa | 1780.943684 | 2206.578352 | 1993.761018 | 0.310146178 |
| homeostatic | 9dpa | 505.4191413 | 704.3763058 | 604.8977236 | 0.478200174 |
| homeostatic | 9dpa | 101.6748317 | 55.16952929 | 78.42218048 | -0.894079819 |
| homeostatic | 9dpa | 154.9611325 | 124.6368258 | 139.7989792 | -0.322887877 |
| homeostatic | 9dpa | 71.76375158 | 130.528263 | 101.1460073 | 0.855772979 |
| homeostatic | 9dpa | 4576.9637 | 3983.307164 | 4280.135432 | -0.200023026 |
| homeostatic | 9dpa | 509.1120425 | 370.1578746 | 439.6349585 | -0.463242612 |
| homeostatic | 9dpa | 453.5653595 | 330.18776 | 391.8765598 | -0.45947861 |
| homeostatic | 9dpa | 118.8245221 | 82.39139741 | 100.6079598 | -0.526442233 |
| homeostatic | 9dpa | 19.37994165 | 35.45321564 | 27.41657865 | 0.886195034 |
| homeostatic | 9dpa | 148.3566521 | 269.5636834 | 208.9601677 | 0.858504851 |
| homeostatic | 9dpa | 94.24250373 | 134.2079364 | 114.2252201 | 0.510256575 |
| homeostatic | 9dpa | 33.46034335 | 62.88863883 | 48.17449109 | 0.904658012 |
| homeostatic | 9dpa | 65.91278272 | 135.6403771 | 100.7765799 | 1.034512957 |
| homeostatic | 9dpa | 0 | 26.68399177 | 13.34199589 | 7.129121385 |
| homeostatic | 9dpa | 211.6681994 | 135.3500596 | 173.5091295 | -0.644474877 |
| homeostatic | 9dpa | 153.0852711 | 422.0619597 | 287.5736154 | 1.460527262 |
| homeostatic | 9dpa | 30.48847186 | 7.098491811 | 18.79348184 | -2.069500493 |
| homeostatic | 9dpa | 135.7405403 | 92.62066984 | 114.1806051 | -0.54893554 |
| homeostatic | 9dpa | 44.05232236 | 23.35432838 | 33.70332537 | -0.920249165 |
| homeostatic | 9dpa | 1834.734396 | 2180.393076 | 2007.563736 | 0.249786761 |
| homeostatic | 9dpa | 98.62981466 | 140.966257 | 119.7980358 | 0.514375579 |
| homeostatic | 9dpa | 995.6798983 | 1157.424468 | 1076.552183 | 0.218166314 |
| homeostatic | 9dpa | 929.2290656 | 1170.572422 | 1049.900744 | 0.333260318 |
| homeostatic | 9dpa | 12.44353236 | 34.42792793 | 23.43573014 | 1.475914527 |
| homeostatic | 9dpa | 175.0518854 | 301.3258082 | 238.1888468 | 0.783216196 |
| homeostatic | 9dpa | 422.1683546 | 861.7220034 | 641.945179 | 1.028608392 |
| homeostatic | 9dpa | 1280.549124 | 1854.841819 | 1567.695471 | 0.535035844 |
| homeostatic | 9dpa | 1841.201074 | 2343.914935 | 2092.558004 | 0.349200079 |

| | | | | | |
|---|---|---|---|---|---|
| homeostatic | 9dpa | 54341.37537 | 68750.01267 | 61545.69402 | 0.339316699 |
| homeostatic | 9dpa | 1271.820576 | 1562.481168 | 1417.150872 | 0.297969478 |
| homeostatic | 9dpa | 117.6919019 | 67.32276365 | 92.50733277 | -0.804985583 |
| homeostatic | 9dpa | 1252.583557 | 916.7568755 | 1084.670216 | -0.451312535 |
| homeostatic | 9dpa | 71.6779529 | 100.0738229 | 85.87588791 | 0.486204983 |
| homeostatic | 9dpa | 79.20575115 | 3.506298422 | 41.35602479 | -4.452370198 |
| homeostatic | 9dpa | 36.75553947 | 20.56053468 | 28.65803707 | -0.858709201 |
| homeostatic | 9dpa | 84.48048489 | 57.39889679 | 70.93969084 | -0.563137507 |
| homeostatic | 9dpa | 26.56683602 | 47.67458588 | 37.12071095 | 0.842879583 |
| homeostatic | 9dpa | 735.6940527 | 994.9980789 | 865.3460658 | 0.43686463 |
| homeostatic | 9dpa | 330.2133629 | 124.9321456 | 227.5727543 | -1.403893908 |
| homeostatic | 9dpa | 135.0701168 | 178.5743905 | 156.8222536 | 0.401430248 |
| homeostatic | 9dpa | 209.914229 | 272.4796241 | 241.1969266 | 0.371912821 |
| homeostatic | 9dpa | 424.8387961 | 190.5976745 | 307.7182353 | -1.157404098 |
| homeostatic | 9dpa | 0 | 27.28555583 | 13.64277791 | 7.158914182 |
| homeostatic | 9dpa | 173.915859 | 132.7311291 | 153.3234941 | -0.397705893 |
| homeostatic | 9dpa | 333.1056286 | 457.7975283 | 395.4515785 | 0.457559063 |
| homeostatic | 9dpa | 61.57913424 | 34.77770844 | 48.17842134 | -0.844551957 |
| homeostatic | 9dpa | 2707.452211 | 3225.140709 | 2966.29646 | 0.252235307 |
| homeostatic | 9dpa | 50.54764896 | 27.60210036 | 39.07487466 | -0.860723094 |
| homeostatic | 9dpa | 146.596972 | 48.4594455 | 97.52820873 | -1.604027026 |
| homeostatic | 9dpa | 13.19079989 | 64.46276283 | 38.82678136 | 2.284854143 |
| homeostatic | 9dpa | 91.70413687 | 0 | 45.85206843 | -9.049554399 |
| homeostatic | 9dpa | 94.18140916 | 0 | 47.09070458 | -9.088262489 |
| homeostatic | 9dpa | 97.27727355 | 0 | 48.63863677 | -9.134720709 |
| homeostatic | 9dpa | 102.2548263 | 157.5973436 | 129.926085 | 0.624805638 |
| homeostatic | 9dpa | 261.065062 | 424.772873 | 342.9189675 | 0.704458261 |
| homeostatic | 9dpa | 144.099352 | 242.6356156 | 193.3674838 | 0.755876326 |
| homeostatic | 9dpa | 195.3697996 | 137.32307 | 166.3464348 | -0.51740041 |
| homeostatic | 9dpa | 256.8824133 | 181.1405119 | 219.0114626 | -0.498133521 |
| homeostatic | 9dpa | 895.8974701 | 653.9855436 | 774.9415069 | -0.456741952 |
| homeostatic | 9dpa | 107.9491258 | 57.81715592 | 82.88314086 | -0.913259654 |
| homeostatic | 9dpa | 100.3576437 | 33.14053203 | 66.74908787 | -1.596774962 |
| homeostatic | 9dpa | 131.5601599 | 68.3911227 | 99.97564128 | -0.940514802 |
| homeostatic | 9dpa | 975.2499874 | 736.9835148 | 856.1167511 | -0.405366437 |
| homeostatic | 9dpa | 60.02748927 | 94.44937621 | 77.23843274 | 0.648056586 |
| homeostatic | 9dpa | 296.8467506 | 222.6679555 | 259.7573531 | -0.413022524 |
| homeostatic | 9dpa | 505.9302865 | 812.0711231 | 659.0007048 | 0.681660109 |
| homeostatic | 9dpa | 29.48917015 | 84.28296481 | 56.88606748 | 1.5135734 |
| homeostatic | 9dpa | 634.5373425 | 823.3434193 | 728.9403809 | 0.375158501 |
| homeostatic | 9dpa | 278.1829295 | 193.5908297 | 235.8868796 | -0.526091184 |
| homeostatic | 9dpa | 30.64794503 | 7.055176479 | 18.85156075 | -2.119126969 |
| homeostatic | 9dpa | 53.26721647 | 14.67248813 | 33.9698523 | -1.866787914 |
| homeostatic | 9dpa | 131.8915712 | 76.0161196 | 103.9538454 | -0.783002392 |
| homeostatic | 9dpa | 113.2666749 | 67.15323944 | 90.20995715 | -0.754443501 |

| | | | | | |
|---|---|---|---|---|---|
| homeostatic | 9dpa | 616.9894097 | 378.6752888 | 497.8323493 | -0.707003436 |
| homeostatic | 9dpa | 233.9337556 | 308.3133917 | 271.1235737 | 0.40236851 |
| homeostatic | 9dpa | 165.8882685 | 116.9586038 | 141.4234362 | -0.501342638 |
| homeostatic | 9dpa | 1967.078224 | 2882.625416 | 2424.85182 | 0.551797163 |
| homeostatic | 9dpa | 443.1461714 | 530.9339311 | 487.0400512 | 0.260801087 |
| homeostatic | 9dpa | 23.21320373 | 58.43538378 | 40.82429376 | 1.31684035 |
| homeostatic | 9dpa | 214.817064 | 295.2942642 | 255.0556641 | 0.465440462 |
| homeostatic | 9dpa | 87.76599817 | 0 | 43.88299908 | -8.986434226 |
| homeostatic | 9dpa | 412.2957777 | 343.2842816 | 377.7900297 | -0.263753921 |
| homeostatic | 9dpa | 2543.623829 | 2983.4621 | 2763.542964 | 0.231401935 |
| homeostatic | 9dpa | 155.9565461 | 107.0666399 | 131.511593 | -0.544972769 |
| homeostatic | 9dpa | 105.4635453 | 56.44979641 | 80.95667085 | -0.894944149 |
| homeostatic | 9dpa | 35.32528937 | 92.47790183 | 63.9015956 | 1.386530359 |
| homeostatic | 9dpa | 25.26356695 | 0 | 12.63178348 | -7.189271894 |
| homeostatic | 9dpa | 528.7803139 | 308.5814702 | 418.6808921 | -0.777119125 |
| homeostatic | 9dpa | 93.16381531 | 189.2606895 | 141.2122524 | 1.022165209 |
| homeostatic | 9dpa | 20.9239611 | 72.63397998 | 46.77897054 | 1.793788995 |
| homeostatic | 9dpa | 270.820378 | 187.31534 | 229.067859 | -0.534894172 |
| homeostatic | 9dpa | 60.3611506 | 162.5544906 | 111.4578206 | 1.430311184 |
| homeostatic | 9dpa | 167.466121 | 225.2434091 | 196.3547651 | 0.430758592 |
| homeostatic | 9dpa | 49.49828752 | 27.36348134 | 38.43088443 | -0.881186466 |
| homeostatic | 9dpa | 5.546686539 | 124.4477511 | 64.99721884 | 4.494043923 |
| homeostatic | 9dpa | 509.1623863 | 743.3446305 | 626.2535084 | 0.545711438 |
| homeostatic | 9dpa | 647.7308047 | 770.8997699 | 709.3152873 | 0.250393376 |
| homeostatic | 9dpa | 397.5587784 | 314.2949812 | 355.9268798 | -0.336141732 |
| homeostatic | 9dpa | 146.6988037 | 189.1331641 | 167.9159839 | 0.361664002 |
| homeostatic | 9dpa | 66.45780624 | 30.90033686 | 48.67907155 | -1.101321883 |
| homeostatic | 9dpa | 332.7400464 | 388.6762457 | 360.708146 | 0.22564935 |
| homeostatic | 9dpa | 4746.411209 | 3912.49418 | 4329.452695 | -0.27887247 |
| homeostatic | 9dpa | 89.45889262 | 0 | 44.72944631 | -9.013814874 |
| homeostatic | 9dpa | 89.98559052 | 0 | 44.99279526 | -9.022212853 |
| homeostatic | 9dpa | 440.1452999 | 535.7975722 | 487.9714361 | 0.288025865 |
| homeostatic | 9dpa | 0 | 25.32172338 | 12.66086169 | 7.051750528 |
| homeostatic | 9dpa | 47.41657458 | 25.25542642 | 36.3360005 | -0.902244812 |
| homeostatic | 9dpa | 57.69673336 | 34.17485603 | 45.9357947 | -0.76280091 |
| homeostatic | 9dpa | 56.86074648 | 30.89103493 | 43.87589071 | -0.899221031 |
| homeostatic | 9dpa | 2593.77468 | 3129.104264 | 2861.439472 | 0.271599449 |
| homeostatic | 9dpa | 200.3841922 | 107.4220823 | 153.9031372 | -0.905551813 |
| homeostatic | 9dpa | 23.71509963 | 0 | 11.85754982 | -7.098887423 |
| homeostatic | 9dpa | 348.9717225 | 507.1496165 | 428.0606695 | 0.5375271 |
| homeostatic | 9dpa | 6894.024408 | 4381.344382 | 5637.684395 | -0.653962789 |
| homeostatic | 9dpa | 42.51924219 | 74.60858041 | 58.5639113 | 0.798381635 |
| homeostatic | 9dpa | 919.9510693 | 777.2247391 | 848.5879042 | -0.244400044 |
| homeostatic | 9dpa | 96.7735211 | 0 | 48.38676055 | -9.127136495 |
| homeostatic | 9dpa | 289.5175161 | 162.7941713 | 226.1558437 | -0.833264892 |

| | | | | | |
|---|---|---|---|---|---|
| homeostatic | 9dpa | 616.9920445 | 1000.304385 | 808.6482148 | 0.696555555 |
| homeostatic | 9dpa | 859.0494111 | 635.3894182 | 747.2194146 | -0.434664602 |
| homeostatic | 9dpa | 62.29088131 | 19.46155646 | 40.87621888 | -1.660400666 |
| homeostatic | 9dpa | 625.2746125 | 504.9583523 | 565.1164824 | -0.310526616 |
| homeostatic | 9dpa | 20.25338856 | 58.02154725 | 39.13746791 | 1.519464895 |
| homeostatic | 9dpa | 423.6365381 | 698.95813 | 561.297334 | 0.722789361 |
| homeostatic | 9dpa | 30.04509815 | 13.03817817 | 21.54163816 | -1.200528733 |
| homeostatic | 9dpa | 613.6173996 | 846.0893895 | 729.8533946 | 0.463536197 |
| homeostatic | 9dpa | 1907.156026 | 1349.336302 | 1628.246164 | -0.500357342 |
| homeostatic | 9dpa | 463.4683797 | 181.0752756 | 322.2718276 | -1.358756706 |
| homeostatic | 9dpa | 106.0254398 | 38.42235277 | 72.22389631 | -1.473819827 |
| homeostatic | 9dpa | 94.4612371 | 148.7119718 | 121.5866045 | 0.656709529 |
| homeostatic | 9dpa | 141.8530171 | 104.9423274 | 123.3976722 | -0.443044598 |
| homeostatic | 9dpa | 35.53527052 | 13.74408007 | 24.6396753 | -1.367265569 |
| homeostatic | 9dpa | 40.76595965 | 23.9413104 | 32.35363502 | -0.752623403 |
| homeostatic | 9dpa | 43.17170956 | 6.71631458 | 24.94401207 | -2.655683312 |
| homeostatic | 9dpa | 1866.075685 | 2098.331155 | 1982.20342 | 0.168513054 |
| homeostatic | 9dpa | 46.46645594 | 9.553870606 | 28.01016327 | -2.261358153 |
| homeostatic | 9dpa | 82.30758804 | 111.3089329 | 96.80826046 | 0.442542106 |
| homeostatic | 9dpa | 142.0091436 | 225.4790789 | 183.7441113 | 0.665328901 |
| homeostatic | 9dpa | 311.1890415 | 225.3591286 | 268.2740851 | -0.467492723 |
| homeostatic | 9dpa | 52.89717254 | 35.13655778 | 44.01686516 | -0.606187079 |
| homeostatic | 9dpa | 78.01353758 | 133.932273 | 105.9729053 | 0.774346225 |
| homeostatic | 9dpa | 43610.83023 | 71203.7056 | 57407.26791 | 0.707264927 |
| homeostatic | 9dpa | 78.35796969 | 35.07919513 | 56.71858241 | -1.161760269 |
| homeostatic | 9dpa | 44.59049141 | 17.68948185 | 31.13998663 | -1.322355598 |
| homeostatic | 9dpa | 1444.656719 | 1715.769992 | 1580.213356 | 0.249260149 |
| homeostatic | 9dpa | 6.48868355 | 27.79087889 | 17.13978122 | 2.09614025 |
| homeostatic | 9dpa | 33.60511965 | 77.09117638 | 55.34814802 | 1.190517434 |
| homeostatic | 9dpa | 4698.094019 | 5312.870557 | 5005.482288 | 0.177166826 |
| homeostatic | 9dpa | 1020.223165 | 784.4978237 | 902.3604943 | -0.379518226 |
| homeostatic | 9dpa | 165.3332856 | 243.3029798 | 204.3181327 | 0.555701609 |
| homeostatic | 9dpa | 370.7902424 | 257.4534734 | 314.1218579 | -0.530277642 |
| homeostatic | 9dpa | 223.8125047 | 287.0161302 | 255.4143175 | 0.362646557 |
| homeostatic | 9dpa | 2036.570627 | 2369.400508 | 2202.985567 | 0.218704994 |
| homeostatic | 9dpa | 700.1225569 | 1152.476607 | 926.2995817 | 0.71987331 |
| homeostatic | 9dpa | 265.0708272 | 155.3415868 | 210.206207 | -0.765715863 |
| homeostatic | 9dpa | 86.79672527 | 0 | 43.39836263 | -8.970408148 |
| homeostatic | 9dpa | 1094.487828 | 753.6936163 | 924.090722 | -0.536831336 |
| homeostatic | 9dpa | 293.5219257 | 207.4508727 | 250.4863992 | -0.49645953 |
| homeostatic | 9dpa | 700.5437748 | 984.7828342 | 842.6633045 | 0.490941134 |
| homeostatic | 9dpa | 160.9934602 | 207.027677 | 184.0105686 | 0.358834022 |
| homeostatic | 9dpa | 863.6862247 | 2120.929821 | 1492.308023 | 1.296315644 |
| homeostatic | 9dpa | 325.5989445 | 375.5765024 | 350.5877235 | 0.208170632 |
| homeostatic | 9dpa | 190.4210236 | 126.3463396 | 158.3836816 | -0.593362486 |

| | | | | | |
|---|---|---|---|---|---|
| homeostatic | 9dpa | 194.1851785 | 353.4878317 | 273.8365051 | 0.867082428 |
| homeostatic | 9dpa | 196.4159495 | 293.6125579 | 245.0142537 | 0.579016931 |
| homeostatic | 9dpa | 7034.98093 | 8750.869209 | 7892.925069 | 0.315270227 |
| homeostatic | 9dpa | 18.11734505 | 47.69769778 | 32.90752141 | 1.391418537 |
| homeostatic | 9dpa | 91.28291503 | 203.896075 | 147.589495 | 1.158950471 |
| homeostatic | 9dpa | 32.91647215 | 15.01595807 | 23.96621511 | -1.155312788 |
| homeostatic | 9dpa | 396.1877346 | 500.6432632 | 448.4154989 | 0.336979329 |
| homeostatic | 9dpa | 84.37155975 | 59.05276121 | 71.71216048 | -0.520061915 |
| homeostatic | 9dpa | 135.0721023 | 230.4195981 | 182.7458502 | 0.768094361 |
| homeostatic | 9dpa | 177.550133 | 98.80431897 | 138.177226 | -0.854092488 |
| homeostatic | 9dpa | 29.36424859 | 61.93350483 | 45.64887671 | 1.087551061 |
| homeostatic | 9dpa | 779.1950307 | 927.4010935 | 853.2980621 | 0.254481172 |
| homeostatic | 9dpa | 93.23448836 | 64.04498694 | 78.63973765 | -0.554020367 |
| homeostatic | 9dpa | 302.940035 | 158.6187332 | 230.7793841 | -0.9356089 |
| homeostatic | 9dpa | 503.9051995 | 589.630704 | 546.7679517 | 0.228017357 |
| homeostatic | 9dpa | 278.4545838 | 335.2004888 | 306.8275363 | 0.266578155 |
| homeostatic | 9dpa | 6968.96004 | 8100.729577 | 7534.844808 | 0.21721333 |
| homeostatic | 9dpa | 6405.292746 | 9457.630113 | 7931.461429 | 0.562292686 |
| homeostatic | 9dpa | 84.52290763 | 0 | 42.26145381 | -8.932100142 |
| homeostatic | 9dpa | 652.8482493 | 533.4917548 | 593.1700021 | -0.295273923 |
| homeostatic | 9dpa | 845.3846419 | 679.0569851 | 762.2208135 | -0.316802099 |
| homeostatic | 9dpa | 9.036509041 | 28.94597935 | 18.99124419 | 1.680643753 |
| homeostatic | 9dpa | 145.7144886 | 219.1457095 | 182.430099 | 0.58962352 |
| homeostatic | 9dpa | 478.8319777 | 571.903769 | 525.3678733 | 0.258598381 |
| homeostatic | 9dpa | 690.5200294 | 819.914659 | 755.2173442 | 0.25035668 |
| homeostatic | 9dpa | 97.79490196 | 43.09826336 | 70.44658266 | -1.190310589 |
| homeostatic | 9dpa | 335.2011311 | 252.8722287 | 294.0366799 | -0.403010674 |
| homeostatic | 9dpa | 929.8056914 | 1288.472934 | 1109.139313 | 0.471725038 |
| homeostatic | 9dpa | 809.0126516 | 685.5761865 | 747.2944191 | -0.241221014 |
| homeostatic | 9dpa | 107.392907 | 44.74503608 | 76.06897153 | -1.263140806 |
| homeostatic | 9dpa | 2334.886449 | 1748.259859 | 2041.573154 | -0.417326357 |
| homeostatic | 9dpa | 167.0008605 | 90.05901654 | 128.5299385 | -0.886394819 |
| homeostatic | 9dpa | 1316.73749 | 989.0741721 | 1152.905831 | -0.414332603 |
| homeostatic | 9dpa | 3.338564462 | 62.63581859 | 32.98719153 | 4.242084011 |
| homeostatic | 9dpa | 216.2388615 | 175.6356078 | 195.9372346 | -0.308545684 |
| homeostatic | 9dpa | 52.12964451 | 110.2373273 | 81.18348593 | 1.077494449 |
| homeostatic | 9dpa | 270.9622076 | 847.7251277 | 559.3436676 | 1.645036934 |
| homeostatic | 9dpa | 202.632319 | 107.7269217 | 155.1796203 | -0.907603277 |
| homeostatic | 9dpa | 151.4910216 | 20.68470988 | 86.08786573 | -2.863646724 |
| homeostatic | 9dpa | 28.83170291 | 75.99179164 | 52.41174728 | 1.399852117 |
| homeostatic | 9dpa | 1552.42144 | 1006.49087 | 1279.456155 | -0.626318192 |
| homeostatic | 9dpa | 23.13764922 | 52.57467961 | 37.85616442 | 1.189837799 |
| homeostatic | 9dpa | 63.68673015 | 122.7362921 | 93.21151111 | 0.943424632 |
| homeostatic | 9dpa | 670.8202986 | 549.3127357 | 610.0665172 | -0.288449369 |
| homeostatic | 9dpa | 0 | 96.41964274 | 48.20982137 | 8.980809746 |

| | | | | | |
|---|---|---|---|---|---|
| homeostatic | 9dpa | 133.2494664 | 78.90282854 | 106.0761475 | -0.759954935 |
| homeostatic | 9dpa | 160.0671298 | 98.00472864 | 129.0359292 | -0.713941886 |
| homeostatic | 9dpa | 125.6160783 | 178.8676571 | 152.2418677 | 0.509952354 |
| homeostatic | 9dpa | 26.7954675 | 60.76462284 | 43.78004517 | 1.179642301 |
| homeostatic | 9dpa | 59.72911575 | 21.61299121 | 40.67105348 | -1.471339175 |
| homeostatic | 9dpa | 13.48285734 | 44.88199753 | 29.18242744 | 1.737624855 |
| homeostatic | 9dpa | 121.8002353 | 67.95975579 | 94.87999554 | -0.842776998 |
| homeostatic | 9dpa | 186.2297159 | 252.3062678 | 219.2679918 | 0.439029685 |
| homeostatic | 9dpa | 6390.340292 | 5187.510073 | 5788.925182 | -0.300990102 |
| homeostatic | 9dpa | 3028.058886 | 2601.664875 | 2814.86188 | -0.219170344 |
| homeostatic | 9dpa | 50.39633511 | 32.50548236 | 41.45090873 | -0.61662835 |
| homeostatic | 9dpa | 178.3415533 | 222.9975629 | 200.6695581 | 0.325341252 |
| homeostatic | 9dpa | 112.3562529 | 67.90036694 | 90.12830993 | -0.715400091 |
| homeostatic | 9dpa | 392.4458285 | 270.4750074 | 331.4604179 | -0.540845793 |
| homeostatic | 9dpa | 130.99611 | 59.2030958 | 95.0996029 | -1.133892638 |
| homeostatic | 9dpa | 925.7788799 | 1274.62375 | 1100.201315 | 0.462671034 |
| homeostatic | 9dpa | 52.14014736 | 28.59643194 | 40.36828965 | -0.847512259 |
| homeostatic | 9dpa | 288.078899 | 340.33251 | 314.2057045 | 0.245923818 |
| homeostatic | 9dpa | 164.7119886 | 119.2467761 | 141.9793824 | -0.479188226 |
| homeostatic | 9dpa | 2037.083871 | 1662.656866 | 1849.870369 | -0.294100691 |
| homeostatic | 9dpa | 2285.767699 | 2470.470301 | 2378.119 | 0.112855767 |
| homeostatic | 9dpa | 338.7378679 | 261.5784607 | 300.1581643 | -0.37275583 |
| homeostatic | 9dpa | 66.27776703 | 6.378321776 | 36.32804441 | -3.354724866 |
| homeostatic | 9dpa | 56.1527579 | 79.64620749 | 67.89948269 | 0.519118528 |
| homeostatic | 9dpa | 0 | 24.73458574 | 12.36729287 | 7.018614931 |
| homeostatic | 9dpa | 165.4021922 | 236.6046996 | 201.0034459 | 0.516726106 |
| homeostatic | 9dpa | 24.90910845 | 0 | 12.45455422 | -7.169048147 |
| homeostatic | 9dpa | 1024.436154 | 707.5527384 | 865.9944461 | -0.533796796 |
| homeostatic | 9dpa | 611.8330092 | 402.4916464 | 507.1623278 | -0.603753005 |
| homeostatic | 9dpa | 79.82049368 | 50.17275253 | 64.99662311 | -0.684585052 |
| homeostatic | 9dpa | 47.00812585 | 29.47412419 | 38.24112502 | -0.671219666 |
| homeostatic | 9dpa | 80.76537984 | 0 | 40.38268992 | -8.866523875 |
| homeostatic | 9dpa | 5616.58755 | 7056.263734 | 6336.425642 | 0.329347589 |
| homeostatic | 9dpa | 26.21191966 | 570.1783534 | 298.1951365 | 4.443242407 |
| homeostatic | 9dpa | 253.9007574 | 317.1878214 | 285.5442894 | 0.326091403 |
| homeostatic | 9dpa | 47.59380758 | 21.61843087 | 34.60611922 | -1.131234951 |
| homeostatic | 9dpa | 545.9910157 | 464.3311731 | 505.1610944 | -0.236863681 |
| homeostatic | 9dpa | 232.2349177 | 348.0685369 | 290.1517273 | 0.581847024 |
| homeostatic | 9dpa | 358.1471612 | 293.6147866 | 325.8809739 | -0.284427142 |
| homeostatic | 9dpa | 21.32909326 | 66.51820924 | 43.92365125 | 1.645471324 |
| homeostatic | 9dpa | 172.9927286 | 74.67681172 | 123.8347702 | -1.210035975 |
| homeostatic | 9dpa | 239.156919 | 194.3626127 | 216.7597659 | -0.291605625 |
| homeostatic | 9dpa | 230.5828579 | 137.8565956 | 184.2197268 | -0.744804581 |
| homeostatic | 9dpa | 1473.231099 | 1892.337868 | 1682.784483 | 0.361955589 |
| homeostatic | 9dpa | 406.3500792 | 472.504411 | 439.4272451 | 0.21827762 |

| | | | | | |
|---|---|---|---|---|---|
| homeostatic | 9dpa | 39002.44038 | 61342.04846 | 50172.24442 | 0.653324464 |
| homeostatic | 9dpa | 137.7140878 | 271.1174327 | 204.4157602 | 0.97446716 |
| homeostatic | 9dpa | 279.4666062 | 149.5510893 | 214.5088478 | -0.907733696 |
| homeostatic | 9dpa | 58.96967963 | 34.34604816 | 46.6578639 | -0.78099981 |
| homeostatic | 9dpa | 336.2853422 | 496.0722679 | 416.1788051 | 0.558422526 |
| homeostatic | 9dpa | 486.9484457 | 272.0336657 | 379.4910557 | -0.840652885 |
| homeostatic | 9dpa | 64.57785346 | 95.03211203 | 79.80498275 | 0.571819989 |
| homeostatic | 9dpa | 794.8209513 | 1088.936022 | 941.8784868 | 0.455518352 |
| homeostatic | 9dpa | 86.50908037 | 155.5172648 | 121.0131726 | 0.846297845 |
| homeostatic | 9dpa | 52.28289221 | 25.62450521 | 38.95369871 | -1.024495178 |
| homeostatic | 9dpa | 984.2271636 | 867.7333917 | 925.9802777 | -0.180807387 |
| homeostatic | 9dpa | 106.7526364 | 82.09203653 | 94.42233646 | -0.386191287 |
| homeostatic | 9dpa | 923.1365818 | 596.1569583 | 759.6467701 | -0.632324873 |
| homeostatic | 9dpa | 1041.54582 | 777.045532 | 909.2956762 | -0.422832835 |
| homeostatic | 9dpa | 10.78737733 | 33.08879914 | 21.93808824 | 1.59634983 |
| homeostatic | 9dpa | 22.61888471 | 41.86786319 | 32.24337395 | 0.892625832 |
| homeostatic | 9dpa | 539.615395 | 687.814158 | 613.7147765 | 0.352522517 |
| homeostatic | 9dpa | 142.6797158 | 100.9688745 | 121.8242951 | -0.500082099 |
| homeostatic | 9dpa | 2.782137051 | 45.89340173 | 24.33776939 | 4.060422266 |
| homeostatic | 9dpa | 1870.785864 | 1575.869801 | 1723.327832 | -0.248548265 |
| homeostatic | 9dpa | 203.0186498 | 141.1612775 | 172.0899637 | -0.52650686 |
| homeostatic | 9dpa | 277.8276665 | 329.6976971 | 303.7626818 | 0.253396001 |
| homeostatic | 9dpa | 204.8844246 | 155.2041971 | 180.0443108 | -0.404920806 |
| homeostatic | 9dpa | 113.565682 | 142.4363377 | 128.0010098 | 0.330078185 |
| homeostatic | 9dpa | 92.65265772 | 64.12505479 | 78.38885625 | -0.51416265 |
| homeostatic | 9dpa | 4.349833827 | 192.9603995 | 98.65511665 | 5.47471993 |
| homeostatic | 9dpa | 1729.317212 | 1419.910993 | 1574.614103 | -0.283715952 |
| homeostatic | 9dpa | 35.21659536 | 104.0461216 | 69.63135847 | 1.563617662 |
| homeostatic | 9dpa | 197.0963821 | 393.6924178 | 295.3944 | 0.99746637 |
| homeostatic | 9dpa | 98.30346429 | 166.2874471 | 132.2954557 | 0.761149748 |
| homeostatic | 9dpa | 106.6056349 | 80.77684319 | 93.69123907 | -0.407860201 |
| homeostatic | 9dpa | 79.89118917 | 0 | 39.94559458 | -8.850770951 |
| homeostatic | 9dpa | 12.04246769 | 138.4367977 | 75.23963269 | 3.524983021 |
| homeostatic | 9dpa | 94.34284545 | 232.7959072 | 163.5693763 | 1.302699558 |
| homeostatic | 9dpa | 69.42162722 | 98.0316338 | 83.72663051 | 0.495450374 |
| homeostatic | 9dpa | 41.47602407 | 140.4690365 | 90.97253027 | 1.76065186 |
| homeostatic | 9dpa | 36.59911501 | 21.65581301 | 29.12746401 | -0.774880003 |
| homeostatic | 9dpa | 22.6194185 | 0 | 11.30970925 | -7.030578408 |
| homeostatic | 9dpa | 551.8962503 | 36.42293827 | 294.1595943 | -3.922219046 |
| homeostatic | 9dpa | 126.2250059 | 190.7735643 | 158.4992851 | 0.593536352 |
| homeostatic | 9dpa | 82.39766639 | 0 | 41.1988332 | -8.895408319 |
| homeostatic | 9dpa | 2432.919949 | 1952.272355 | 2192.596152 | -0.317111871 |
| homeostatic | 9dpa | 62.5858673 | 88.48652095 | 75.53619412 | 0.496120548 |
| homeostatic | 9dpa | 0 | 90.59332 | 45.29666 | 8.891074846 |
| homeostatic | 9dpa | 67.07070501 | 3.824501538 | 35.44760328 | -4.110337171 |

| | | | | | |
|---|---|---|---|---|---|
| homeostatic | 9dpa | 1037.729487 | 1218.991605 | 1128.360546 | 0.231771926 |
| homeostatic | 9dpa | 341.1402826 | 279.9823558 | 310.5613192 | -0.287270092 |
| homeostatic | 9dpa | 846.0531696 | 552.6488026 | 699.3509861 | -0.613326925 |
| homeostatic | 9dpa | 1928.61451 | 1520.53324 | 1724.573875 | -0.34365937 |
| homeostatic | 9dpa | 1263.083188 | 1504.30015 | 1383.691669 | 0.253809902 |
| homeostatic | 9dpa | 232.4613985 | 297.2993632 | 264.8803808 | 0.359016452 |
| homeostatic | 9dpa | 66.72542432 | 196.2480203 | 131.4867223 | 1.557358306 |
| homeostatic | 9dpa | 11459.71761 | 12991.5055 | 12225.61155 | 0.180812987 |
| homeostatic | 9dpa | 307.0315751 | 235.7254512 | 271.3785131 | -0.377674002 |
| homeostatic | 9dpa | 102.9805068 | 166.6610362 | 134.8207715 | 0.700539937 |
| homeostatic | 9dpa | 2115.351238 | 2392.142968 | 2253.747103 | 0.178475065 |
| homeostatic | 9dpa | 7.833988088 | 37.00804436 | 22.42101622 | 2.245366457 |
| homeostatic | 9dpa | 1658.950941 | 856.9442896 | 1257.947615 | -0.952864265 |
| homeostatic | 9dpa | 173.9118974 | 99.07345673 | 136.4926771 | -0.814927612 |
| homeostatic | 9dpa | 179.1502236 | 219.5357603 | 199.342992 | 0.298713562 |
| homeostatic | 9dpa | 2902.284339 | 3406.348625 | 3154.316482 | 0.231806625 |
| homeostatic | 9dpa | 594.0354191 | 772.611633 | 683.3235261 | 0.382102785 |
| homeostatic | 9dpa | 578.9502136 | 261.4615753 | 420.2058944 | -1.148132457 |
| homeostatic | 9dpa | 353.9966107 | 476.5914992 | 415.2940549 | 0.430237077 |
| homeostatic | 9dpa | 0 | 87.74028387 | 43.87014193 | 8.844980762 |
| homeostatic | 9dpa | 0 | 88.32414876 | 44.16207438 | 8.854419392 |
| homeostatic | 9dpa | 14.09485607 | 160.7082821 | 87.40156907 | 3.511557773 |
| homeostatic | 9dpa | 231.0440809 | 125.7149119 | 178.3794964 | -0.881147626 |
| homeostatic | 9dpa | 25.28321882 | 56.09165378 | 40.6874363 | 1.144804791 |
| homeostatic | 9dpa | 383.6437965 | 169.3731881 | 276.5084923 | -1.179368774 |
| homeostatic | 9dpa | 70.17247485 | 41.46272669 | 55.81760077 | -0.778133552 |
| homeostatic | 9dpa | 381.5647188 | 308.7036391 | 345.1341789 | -0.300159027 |
| homeostatic | 9dpa | 79.29911882 | 56.25182927 | 67.77547405 | -0.499741998 |
| homeostatic | 9dpa | 58.92297804 | 38.46446699 | 48.69372251 | -0.612889718 |
| homeostatic | 9dpa | 57.92587851 | 90.81272339 | 74.36930095 | 0.65845949 |
| homeostatic | 9dpa | 71.92608436 | 29.10927023 | 50.5176773 | -1.323047709 |
| homeostatic | 9dpa | 605.7652205 | 476.7920371 | 541.2786288 | -0.345224956 |
| homeostatic | 9dpa | 0 | 24.91833413 | 12.45916706 | 7.028305964 |
| homeostatic | 9dpa | 389.7094429 | 276.3929843 | 333.0512136 | -0.498896974 |
| homeostatic | 9dpa | 447.1243376 | 323.702923 | 385.4136303 | -0.468746076 |
| homeostatic | 9dpa | 84.08679931 | 205.4695189 | 144.7781591 | 1.288350385 |
| homeostatic | 9dpa | 2549.114293 | 2875.074683 | 2712.094488 | 0.174831819 |
| homeostatic | 9dpa | 1650.464643 | 2428.788212 | 2039.626428 | 0.55693462 |
| homeostatic | 9dpa | 100.4134173 | 38.90030698 | 69.65686216 | -1.362189467 |
| homeostatic | 9dpa | 0 | 82.41827321 | 41.20913661 | 8.754950133 |
| homeostatic | 9dpa | 450.5095616 | 569.3134213 | 509.9114915 | 0.335575259 |
| homeostatic | 9dpa | 205.9156605 | 146.9265268 | 176.4210936 | -0.496608181 |
| homeostatic | 9dpa | 367.7931178 | 644.4927179 | 506.1429178 | 0.808614135 |
| homeostatic | 9dpa | 460.9746679 | 282.9964068 | 371.9855374 | -0.700293079 |
| homeostatic | 9dpa | 0 | 22.9847477 | 11.49237385 | 6.9131528 |

| | | | | | |
|---|---|---|---|---|---|
| homeostatic | 9dpa | 214.9740036 | 123.1220657 | 169.0480347 | -0.806765765 |
| homeostatic | 9dpa | 37.01097382 | 18.51662602 | 27.76379992 | -1.001218707 |
| homeostatic | 9dpa | 370.9267572 | 461.8263214 | 416.3765393 | 0.319410491 |
| homeostatic | 9dpa | 355.1844611 | 287.7240474 | 321.4542543 | -0.303045047 |
| homeostatic | 9dpa | 889.1474785 | 1271.808586 | 1080.478032 | 0.517912951 |
| homeostatic | 9dpa | 836.4415947 | 696.5382465 | 766.4899206 | -0.26676655 |
| homeostatic | 9dpa | 766.6319887 | 540.4823604 | 653.5571746 | -0.500728581 |
| homeostatic | 9dpa | 122.9692652 | 51.98472759 | 87.47699641 | -1.239587007 |
| homeostatic | 9dpa | 65.96507991 | 98.69223419 | 82.32865705 | 0.58586822 |
| homeostatic | 9dpa | 56537.63315 | 66649.09176 | 61593.36245 | 0.23734605 |
| homeostatic | 9dpa | 34.96440735 | 58.31832517 | 46.64136626 | 0.748556277 |
| homeostatic | 9dpa | 1366.337911 | 850.8408741 | 1108.589393 | -0.682762627 |
| homeostatic | 9dpa | 8130.481057 | 9439.41697 | 8784.949014 | 0.215693662 |
| homeostatic | 9dpa | 1367.414699 | 1060.670234 | 1214.042466 | -0.366281137 |
| homeostatic | 9dpa | 13.54140054 | 38.06528645 | 25.80334349 | 1.479433397 |
| homeostatic | 9dpa | 5783.296891 | 8235.525125 | 7009.411008 | 0.510115203 |
| homeostatic | 9dpa | 105.6476047 | 64.38834497 | 85.01797485 | -0.726868412 |
| homeostatic | 9dpa | 399.9474375 | 291.7779949 | 345.8627162 | -0.458432415 |
| homeostatic | 9dpa | 779.8660424 | 652.3278222 | 716.0969323 | -0.253550313 |
| homeostatic | 9dpa | 543.1875438 | 397.9969673 | 470.5922555 | -0.452448581 |
| homeostatic | 9dpa | 556.636715 | 678.1009649 | 617.3688399 | 0.28538678 |
| homeostatic | 9dpa | 234.9851873 | 176.2848248 | 205.635006 | -0.416954829 |
| homeostatic | 9dpa | 82.08745114 | 54.9576458 | 68.52254847 | -0.566733731 |
| homeostatic | 9dpa | 95.44871976 | 41.01964379 | 68.23418177 | -1.220827887 |
| homeostatic | 9dpa | 973.6857451 | 637.1490241 | 805.4173846 | -0.611190085 |
| homeostatic | 9dpa | 51.9087637 | 32.49978046 | 42.20427208 | -0.684852481 |
| homeostatic | 9dpa | 121.2717886 | 150.6196215 | 135.9457051 | 0.312702742 |
| homeostatic | 9dpa | 74.11244676 | 41.59869132 | 57.85556904 | -0.834885266 |
| homeostatic | 9dpa | 23.72227407 | 57.2425331 | 40.48240358 | 1.256002953 |
| homeostatic | 9dpa | 51.99478387 | 91.49087228 | 71.74282807 | 0.822663311 |
| homeostatic | 9dpa | 0 | 90.47457947 | 45.23728973 | 8.889140756 |
| homeostatic | 9dpa | 70.72524534 | 43.6794767 | 57.20236102 | -0.683603636 |
| homeostatic | 9dpa | 34.5458429 | 13.64475 | 24.09529645 | -1.374105434 |
| homeostatic | 9dpa | 28.81763616 | 68.3139603 | 48.56579823 | 1.251403991 |
| homeostatic | 9dpa | 501.3859647 | 626.7107944 | 564.0483796 | 0.319229295 |
| homeostatic | 9dpa | 416.9673138 | 342.4912296 | 379.7292717 | -0.276206456 |
| homeostatic | 9dpa | 1176.281054 | 1521.308054 | 1348.794554 | 0.372158833 |
| homeostatic | 9dpa | 594.829359 | 483.9144084 | 539.3718837 | -0.299781524 |
| homeostatic | 9dpa | 75.80907942 | 0 | 37.90453971 | -8.775168628 |
| homeostatic | 9dpa | 1680.090088 | 1255.0718 | 1467.580944 | -0.419800665 |
| homeostatic | 9dpa | 197.7310875 | 75.22906464 | 136.4800761 | -1.39340626 |
| homeostatic | 9dpa | 84.5471854 | 35.74324617 | 60.14521578 | -1.223060426 |
| homeostatic | 9dpa | 68.19787886 | 23.85555364 | 46.02671625 | -1.522998954 |
| homeostatic | 9dpa | 48.15310378 | 68.62982986 | 58.39146682 | 0.515371983 |
| homeostatic | 9dpa | 51.4398517 | 30.73655386 | 41.08820278 | -0.756158702 |

| | | | | | |
|---|---|---|---|---|---|
| homeostatic | 9dpa | 27.52118065 | 48.91818592 | 38.21968328 | 0.824090116 |
| homeostatic | 9dpa | 181.841027 | 140.495368 | 161.1681975 | -0.381474149 |
| homeostatic | 9dpa | 65.56399753 | 97.11039312 | 81.33719532 | 0.562514627 |
| homeostatic | 9dpa | 79.64958999 | 0 | 39.82479499 | -8.846353077 |
| homeostatic | 9dpa | 4681.584 | 5567.603028 | 5124.593514 | 0.2501339 |
| homeostatic | 9dpa | 622.607809 | 329.1186306 | 475.8632198 | -0.918209749 |
| homeostatic | 9dpa | 279.1143701 | 69.10707955 | 174.1107248 | -2.01684157 |
| homeostatic | 9dpa | 354.9264691 | 260.6088967 | 307.7676829 | -0.443272585 |
| homeostatic | 9dpa | 45.84788858 | 2.838432056 | 24.34316032 | -3.951124435 |
| homeostatic | 9dpa | 539.8288556 | 402.0945541 | 470.9617048 | -0.428838804 |
| homeostatic | 9dpa | 446.6051394 | 316.0161958 | 381.3106676 | -0.49635964 |
| homeostatic | 9dpa | 178.1410472 | 99.60308986 | 138.8720685 | -0.837048685 |
| homeostatic | 9dpa | 1894.024247 | 1660.300782 | 1777.162514 | -0.191574556 |
| homeostatic | 9dpa | 53.68559988 | 180.1021912 | 116.8938955 | 1.748581871 |
| homeostatic | 9dpa | 85.68899776 | 50.85248457 | 68.27074117 | -0.772497637 |
| homeostatic | 9dpa | 295.5102729 | 465.754831 | 380.632552 | 0.658553534 |
| homeostatic | 9dpa | 1392.201774 | 1060.242422 | 1226.222098 | -0.39389456 |
| homeostatic | 9dpa | 2009.256722 | 1597.409095 | 1803.332909 | -0.332401288 |
| homeostatic | 9dpa | 34.06858925 | 11.01434239 | 22.54146582 | -1.625111253 |
| homeostatic | 9dpa | 162.771932 | 39.19260193 | 100.982267 | -2.065369694 |
| homeostatic | 9dpa | 129.1408875 | 92.32656316 | 110.7337253 | -0.491041488 |
| homeostatic | 9dpa | 55.8597609 | 26.96169082 | 41.41072586 | -1.068848022 |
| homeostatic | 9dpa | 198.0897604 | 125.7425968 | 161.9161786 | -0.65842659 |
| homeostatic | 9dpa | 151.3792558 | 188.5826977 | 169.9809768 | 0.324934629 |
| homeostatic | 9dpa | 128.0835924 | 58.52148114 | 93.30253679 | -1.128918162 |
| homeostatic | 9dpa | 346.6987266 | 177.5418262 | 262.1202764 | -0.967162033 |
| homeostatic | 9dpa | 164.5845609 | 91.04493664 | 127.8147488 | -0.854344074 |
| homeostatic | 9dpa | 96.29032555 | 5.890879467 | 51.09060251 | -4.043986754 |
| homeostatic | 9dpa | 96.29032555 | 5.890879467 | 51.09060251 | -4.043986754 |
| homeostatic | 9dpa | 96.29032555 | 5.890879467 | 51.09060251 | -4.043986754 |
| homeostatic | 9dpa | 96.29032555 | 5.890879467 | 51.09060251 | -4.043986754 |
| homeostatic | 9dpa | 53.36782228 | 33.18282847 | 43.27532538 | -0.695417488 |
| homeostatic | 9dpa | 80.44586674 | 0 | 40.22293337 | -8.860632678 |
| homeostatic | 9dpa | 331.2865122 | 462.1859065 | 396.7362094 | 0.480316157 |
| homeostatic | 9dpa | 112.1581624 | 199.7605399 | 155.9593512 | 0.833020884 |
| homeostatic | 9dpa | 161.9311787 | 125.2762739 | 143.6037263 | -0.35958809 |
| homeostatic | 9dpa | 174.5919109 | 255.0851599 | 214.8385354 | 0.552635306 |
| homeostatic | 9dpa | 76.11359791 | 0 | 38.05679895 | -8.78065499 |
| homeostatic | 9dpa | 350.5832214 | 250.564588 | 300.5739047 | -0.478554893 |
| homeostatic | 9dpa | 7.657359838 | 34.628265 | 21.14281242 | 2.178619345 |
| homeostatic | 9dpa | 922.0144037 | 573.2385374 | 747.6264706 | -0.686417162 |
| homeostatic | 9dpa | 134.691851 | 95.71534621 | 115.2035986 | -0.500192948 |
| homeostatic | 9dpa | 590.0111051 | 461.0175524 | 525.5143287 | -0.356101199 |
| homeostatic | 9dpa | 31.61649912 | 54.12613322 | 42.87131617 | 0.774796161 |
| homeostatic | 9dpa | 2271.271153 | 2704.321039 | 2487.796096 | 0.252280461 |

| | | | | | |
|---|---|---|---|---|---|
| homeostatic | 9dpa | 107.3550513 | 65.3961026 | 86.37557694 | -0.728098836 |
| homeostatic | 9dpa | 494.0757941 | 435.5254614 | 464.8006278 | -0.188036081 |
| homeostatic | 9dpa | 140.2253444 | 85.35583413 | 112.7905893 | -0.725111836 |
| homeostatic | 9dpa | 22.07018743 | 45.22879221 | 33.64948982 | 1.025831445 |
| homeostatic | 9dpa | 226.9074368 | 306.3740242 | 266.6407305 | 0.428727059 |
| homeostatic | 9dpa | 28.94490414 | 73.95016095 | 51.44753255 | 1.345754521 |
| homeostatic | 9dpa | 223.4461068 | 277.7617211 | 250.6039139 | 0.315181822 |
| homeostatic | 9dpa | 329.5563227 | 255.1314879 | 292.3439053 | -0.371365212 |
| homeostatic | 9dpa | 91.80779346 | 65.61485696 | 78.71132521 | -0.475740485 |
| homeostatic | 9dpa | 449.3840764 | 335.0107539 | 392.1974152 | -0.424537176 |
| homeostatic | 9dpa | 47.91460109 | 134.1714575 | 91.04302929 | 1.478170197 |
| homeostatic | 9dpa | 7.772358971 | 25.85639125 | 16.81437511 | 1.738712112 |
| homeostatic | 9dpa | 121.7586959 | 85.24043267 | 103.4995643 | -0.522833283 |
| homeostatic | 9dpa | 1053.407542 | 1311.981781 | 1182.694662 | 0.318254127 |
| homeostatic | 9dpa | 368.859031 | 635.8108819 | 502.3349565 | 0.784901519 |
| homeostatic | 9dpa | 102.5752001 | 150.8472274 | 126.7112137 | 0.553186896 |
| homeostatic | 9dpa | 533.3346133 | 357.3777748 | 445.356194 | -0.577706358 |
| homeostatic | 9dpa | 459.3041321 | 581.4071574 | 520.3556447 | 0.338368465 |
| homeostatic | 9dpa | 180.8045225 | 142.9898201 | 161.8971713 | -0.350003825 |
| homeostatic | 9dpa | 173.7034426 | 214.5244481 | 194.1139453 | 0.308921004 |
| homeostatic | 9dpa | 316.0351411 | 474.3331041 | 395.1841226 | 0.586776656 |
| homeostatic | 9dpa | 332.9368924 | 193.7908754 | 263.3638839 | -0.779743151 |
| homeostatic | 9dpa | 80.62771606 | 110.3959431 | 95.51182959 | 0.443489146 |
| homeostatic | 9dpa | 323.031117 | 239.2351902 | 281.1331536 | -0.432697197 |
| homeostatic | 9dpa | 0 | 23.35127677 | 11.67563839 | 6.93558754 |
| homeostatic | 9dpa | 496.6553102 | 616.4015843 | 556.5284473 | 0.314119573 |
| homeostatic | 9dpa | 41.58763487 | 8.315489406 | 24.95156214 | -2.310174184 |
| homeostatic | 9dpa | 120.2143427 | 181.145549 | 150.6799459 | 0.586781363 |
| homeostatic | 9dpa | 44.86545547 | 22.28189741 | 33.57367644 | -0.999262525 |
| homeostatic | 9dpa | 27.36876352 | 13.01306073 | 20.19091212 | -1.067979177 |
| homeostatic | 9dpa | 1010.977164 | 1274.89083 | 1142.933997 | 0.334931931 |
| homeostatic | 9dpa | 94.95748714 | 8.081578989 | 51.51953306 | -3.54724322 |
| homeostatic | 9dpa | 165.0230925 | 231.3403991 | 198.1817458 | 0.484101405 |
| homeostatic | 9dpa | 368.9467625 | 296.8091939 | 332.8779782 | -0.320764688 |
| homeostatic | 9dpa | 10024.94457 | 11362.52236 | 10693.73346 | 0.180891055 |
| homeostatic | 9dpa | 2175.769917 | 2580.803347 | 2378.286632 | 0.246936534 |
| homeostatic | 9dpa | 37.39663886 | 17.03016077 | 27.21339982 | -1.128725459 |
| homeostatic | 9dpa | 16.29986026 | 40.87538565 | 28.58762295 | 1.319701519 |
| homeostatic | 9dpa | 99.10493353 | 178.0671017 | 138.5860176 | 0.844927735 |
| homeostatic | 9dpa | 139.1739789 | 20.67513735 | 79.92455813 | -2.742012669 |
| homeostatic | 9dpa | 0 | 85.13588018 | 42.56794009 | 8.801474314 |
| homeostatic | 9dpa | 0 | 23.86703328 | 11.93351664 | 6.966768855 |
| homeostatic | 9dpa | 47.0356144 | 2.538090171 | 24.78685229 | -4.225012766 |
| homeostatic | 9dpa | 113.2469365 | 41.40740354 | 77.32717002 | -1.445717341 |
| homeostatic | 9dpa | 781.0514229 | 953.1358924 | 867.0936576 | 0.29012762 |

| | | | | | |
|---|---|---|---|---|---|
| homeostatic | 9dpa | 390.6083513 | 470.7628252 | 430.6855883 | 0.266146417 |
| homeostatic | 9dpa | 275.6355275 | 352.4583955 | 314.0469615 | 0.355321527 |
| homeostatic | 9dpa | 307.177383 | 352.5277744 | 329.8525787 | 0.202957904 |
| homeostatic | 9dpa | 185.8607642 | 49.66630055 | 117.7635324 | -1.904879188 |
| homeostatic | 9dpa | 185.8607642 | 49.66630055 | 117.7635324 | -1.904879188 |
| homeostatic | 9dpa | 1069.883809 | 1292.409102 | 1181.146456 | 0.271873088 |
| homeostatic | 9dpa | 205.4401493 | 388.7525822 | 297.0963657 | 0.920237334 |
| homeostatic | 9dpa | 38.1912663 | 74.18427831 | 56.1877723 | 0.958030524 |
| homeostatic | 9dpa | 523.6112056 | 457.6128582 | 490.6120319 | -0.189674052 |
| homeostatic | 9dpa | 157.3804187 | 244.7953329 | 201.0878758 | 0.637532132 |
| homeostatic | 9dpa | 523.9571534 | 399.4210451 | 461.6890992 | -0.396136214 |
| homeostatic | 9dpa | 38.54347775 | 4.101355262 | 21.32241651 | -3.206172832 |
| homeostatic | 9dpa | 33.35632835 | 63.71630866 | 48.53631851 | 0.93301188 |
| homeostatic | 9dpa | 67.27489088 | 100.5065836 | 83.89073723 | 0.572142127 |
| homeostatic | 9dpa | 40.08330648 | 64.27183054 | 52.17756851 | 0.684672516 |
| homeostatic | 9dpa | 3.02227728 | 81.34397017 | 42.18312372 | 4.746260753 |
| homeostatic | 9dpa | 41.23887416 | 15.94191783 | 28.590396 | -1.357135927 |
| homeostatic | 9dpa | 95.03579965 | 134.0254732 | 114.5306364 | 0.498180187 |
| homeostatic | 9dpa | 172.0128719 | 243.9136665 | 207.9632692 | 0.500306808 |
| homeostatic | 9dpa | 222.4470819 | 186.2274655 | 204.3372737 | -0.256382991 |
| homeostatic | 9dpa | 78.33346156 | 31.94751612 | 55.14048884 | -1.276693953 |
| homeostatic | 9dpa | 1790.989685 | 2335.679857 | 2063.334771 | 0.384158325 |
| homeostatic | 9dpa | 9237.867788 | 10981.87108 | 10109.86943 | 0.24954543 |
| homeostatic | 9dpa | 123.7425057 | 71.26972186 | 97.50611378 | -0.789933179 |
| homeostatic | 9dpa | 54.57226578 | 2.003599098 | 28.28793244 | -4.707165972 |
| homeostatic | 9dpa | 26.1669992 | 0 | 13.0834996 | -7.240798738 |
| homeostatic | 9dpa | 3437.493104 | 2993.660921 | 3215.577013 | -0.199401678 |
| homeostatic | 9dpa | 46.64906516 | 88.99320382 | 67.82113449 | 0.923545214 |
| homeostatic | 9dpa | 235.6151244 | 280.655363 | 258.1352437 | 0.251570282 |
| homeostatic | 9dpa | 724.4873894 | 587.4765918 | 655.9819906 | -0.303518843 |
| homeostatic | 9dpa | 166.0902814 | 105.1317004 | 135.6109909 | -0.658852479 |
| homeostatic | 9dpa | 1977.019242 | 1704.826308 | 1840.922775 | -0.213840921 |
| homeostatic | 9dpa | 139.758382 | 61.96753848 | 100.8629602 | -1.180732101 |
| homeostatic | 9dpa | 2612.221033 | 3060.532263 | 2836.376648 | 0.227676646 |
| homeostatic | 9dpa | 880.4933093 | 1282.165189 | 1081.329249 | 0.541304313 |
| homeostatic | 9dpa | 14.7855521 | 65.00468085 | 39.89511648 | 2.134307774 |
| homeostatic | 9dpa | 1667.966945 | 1972.299228 | 1820.133087 | 0.242981664 |
| homeostatic | 9dpa | 58.69214331 | 11.18047737 | 34.93631034 | -2.391144196 |
| homeostatic | 9dpa | 107.3951078 | 146.6194948 | 127.0073013 | 0.454358379 |
| homeostatic | 9dpa | 75.93017406 | 0 | 37.96508703 | -8.777248627 |
| homeostatic | 9dpa | 838.4397588 | 1018.723612 | 928.5816855 | 0.282625952 |
| homeostatic | 9dpa | 4133.185503 | 4776.919205 | 4455.052354 | 0.209186057 |
| homeostatic | 9dpa | 19343.24212 | 23010.061 | 21176.65156 | 0.250551405 |
| homeostatic | 9dpa | 32.356121 | 14.44916478 | 23.40264289 | -1.179036191 |
| homeostatic | 9dpa | 130.4034386 | 94.25070378 | 112.3270712 | -0.472855598 |

| | | | | | |
|---|---|---|---|---|---|
| homeostatic | 9dpa | 290.6603628 | 348.5004297 | 319.5803963 | 0.2625267 |
| homeostatic | 9dpa | 3396.745153 | 2358.026249 | 2877.385701 | -0.526963355 |
| homeostatic | 9dpa | 0 | 23.10443653 | 11.55221827 | 6.920268328 |
| homeostatic | 9dpa | 55.95324479 | 25.83262202 | 40.89293341 | -1.095947721 |
| homeostatic | 9dpa | 104.1172911 | 70.94726973 | 87.53228044 | -0.55341963 |
| homeostatic | 9dpa | 5899.910971 | 3788.293011 | 4844.101991 | -0.639214192 |
| homeostatic | 9dpa | 75.76767208 | 0 | 37.88383604 | -8.774085099 |
| homeostatic | 9dpa | 98.01692189 | 68.30328062 | 83.16010125 | -0.527843567 |
| homeostatic | 9dpa | 112.6782692 | 253.5466273 | 183.1124483 | 1.172445203 |
| homeostatic | 9dpa | 79.3539563 | 57.24950824 | 68.30173227 | -0.476200715 |
| homeostatic | 9dpa | 1399.665798 | 1754.801622 | 1577.23371 | 0.326585504 |
| homeostatic | 9dpa | 358.4048772 | 550.8753707 | 454.640124 | 0.620738378 |
| homeostatic | 9dpa | 349.7150672 | 271.1671555 | 310.4411114 | -0.367029284 |
| homeostatic | 9dpa | 1281.641131 | 854.9697598 | 1068.305445 | -0.584349906 |
| homeostatic | 9dpa | 7.708315612 | 26.03446687 | 16.87139124 | 1.756147041 |
| homeostatic | 9dpa | 163.6155691 | 63.04770265 | 113.3316359 | -1.380453054 |
| homeostatic | 9dpa | 296.4816203 | 455.3797114 | 375.9306659 | 0.617353915 |
| homeostatic | 9dpa | 555.0897325 | 664.8886718 | 609.9892022 | 0.261531734 |
| homeostatic | 9dpa | 1702.551262 | 1422.539706 | 1562.545484 | -0.260668743 |
| homeostatic | 9dpa | 148.6372377 | 70.97359592 | 109.8054168 | -1.059679117 |
| homeostatic | 9dpa | 25.30201427 | 7.175490817 | 16.23875254 | -1.830647598 |
| homeostatic | 9dpa | 222.3521282 | 154.8006896 | 188.5764089 | -0.522215735 |
| homeostatic | 9dpa | 22010.5608 | 25992.2519 | 24001.40635 | 0.239898009 |
| homeostatic | 9dpa | 136.075125 | 218.5196488 | 177.2973869 | 0.683171883 |
| homeostatic | 9dpa | 379.5415283 | 193.6088305 | 286.5751794 | -0.968424184 |
| homeostatic | 9dpa | 41.6290221 | 70.17528562 | 55.90215386 | 0.760034935 |
| homeostatic | 9dpa | 470.9725407 | 631.4819035 | 551.2272221 | 0.422483842 |
| homeostatic | 9dpa | 136.3563892 | 27.996314 | 82.17635161 | -2.282450316 |
| homeostatic | 9dpa | 331.1801818 | 776.3181183 | 553.74915 | 1.22932485 |
| homeostatic | 9dpa | 195.1013169 | 116.1295685 | 155.6154427 | -0.742817845 |
| homeostatic | 9dpa | 178.5657585 | 17.0047092 | 97.78523384 | -3.388595833 |
| homeostatic | 9dpa | 41.33784685 | 91.66389791 | 66.50087238 | 1.158440207 |
| homeostatic | 9dpa | 132.26387 | 10.08209041 | 71.17298021 | -3.717150361 |
| homeostatic | 9dpa | 132.2099112 | 170.9144331 | 151.5621722 | 0.367003403 |
| homeostatic | 9dpa | 122.9804813 | 341.3134881 | 232.1469847 | 1.472589075 |
| homeostatic | 9dpa | 4581.509983 | 5284.473577 | 4932.99178 | 0.205975949 |
| homeostatic | 9dpa | 315.6535333 | 374.1009095 | 344.8772214 | 0.246677753 |
| homeostatic | 9dpa | 12.14873457 | 31.30967725 | 21.72920591 | 1.365969148 |
| homeostatic | 9dpa | 30.73165556 | 1.669665915 | 16.20066074 | -4.112663663 |
| homeostatic | 9dpa | 6819.176269 | 7541.089623 | 7180.132946 | 0.145438342 |
| homeostatic | 9dpa | 251.316253 | 325.7198439 | 288.5180484 | 0.370474189 |
| homeostatic | 9dpa | 7249.442899 | 8561.5042 | 7905.473549 | 0.240298495 |
| homeostatic | 9dpa | 232.629206 | 341.4152374 | 287.0222217 | 0.556548036 |
| homeostatic | 9dpa | 3740.273232 | 4336.388099 | 4038.330665 | 0.212853272 |
| homeostatic | 9dpa | 930.3602953 | 834.3756107 | 882.367953 | -0.155946416 |

| | | | | | |
|---|---|---|---|---|---|
| homeostatic | 9dpa | 144.0412596 | 300.7842116 | 222.4127356 | 1.063883398 |
| homeostatic | 9dpa | 161.9353889 | 118.3194371 | 140.127413 | -0.458349305 |
| homeostatic | 9dpa | 143.0311958 | 102.5445446 | 122.7878702 | -0.489111841 |
| homeostatic | 9dpa | 196.4209452 | 151.7523869 | 174.0866661 | -0.374700041 |
| homeostatic | 9dpa | 600.8468084 | 764.3465691 | 682.5966888 | 0.348949384 |
| homeostatic | 9dpa | 634.2406862 | 724.159261 | 679.1999736 | 0.192069807 |
| homeostatic | 9dpa | 825.6861432 | 977.7774284 | 901.7317858 | 0.244957121 |
| homeostatic | 9dpa | 98.04875371 | 69.63946034 | 83.84410703 | -0.498340412 |
| homeostatic | 9dpa | 354.0618303 | 208.8534077 | 281.457619 | -0.762598925 |
| homeostatic | 9dpa | 156.941407 | 201.0329219 | 178.9871645 | 0.363469699 |
| homeostatic | 9dpa | 13.73344702 | 38.43334281 | 26.08339492 | 1.47077685 |
| homeostatic | 9dpa | 0 | 22.60443074 | 11.30221537 | 6.887780512 |
| homeostatic | 9dpa | 1248.408855 | 956.168832 | 1102.288844 | -0.385998576 |
| homeostatic | 9dpa | 368.0031753 | 317.3096803 | 342.6564278 | -0.214798265 |
| homeostatic | 9dpa | 109.2634335 | 76.63372903 | 92.94858124 | -0.516020095 |
| homeostatic | 9dpa | 5112.459616 | 4079.580425 | 4596.02002 | -0.325557291 |
| homeostatic | 9dpa | 45.86899953 | 13.70116377 | 29.78508165 | -1.747452299 |
| homeostatic | 9dpa | 534.4804436 | 860.9652005 | 697.7228221 | 0.688645681 |
| homeostatic | 9dpa | 360.6537785 | 430.0078647 | 395.3308216 | 0.249708862 |
| homeostatic | 9dpa | 5224.706115 | 3970.326279 | 4597.516197 | -0.396273949 |
| homeostatic | 9dpa | 135.8768798 | 180.4277002 | 158.15229 | 0.413506011 |
| homeostatic | 9dpa | 1681.447427 | 1959.777408 | 1820.612417 | 0.221201033 |
| homeostatic | 9dpa | 71.04031603 | 0 | 35.52015802 | -8.681199722 |
| homeostatic | 9dpa | 3259.859878 | 3649.164448 | 3454.512163 | 0.162737341 |
| homeostatic | 9dpa | 197.755488 | 310.2602668 | 254.0078774 | 0.650761852 |
| homeostatic | 9dpa | 651.9735947 | 753.7421329 | 702.8578638 | 0.213128309 |
| homeostatic | 9dpa | 70.85334641 | 0 | 35.42667321 | -8.677403654 |
| homeostatic | 9dpa | 95.64298803 | 19.86662901 | 57.75480852 | -2.26170218 |
| homeostatic | 9dpa | 156.5403423 | 216.4523149 | 186.4963286 | 0.472216429 |
| homeostatic | 9dpa | 108.9842968 | 188.191207 | 148.5877519 | 0.788537094 |
| homeostatic | 9dpa | 1975.460977 | 2390.991219 | 2183.226098 | 0.275675134 |
| homeostatic | 9dpa | 1187.820742 | 2345.75361 | 1766.787176 | 0.981310441 |
| homeostatic | 9dpa | 539.6195193 | 407.4380447 | 473.528782 | -0.404438555 |
| homeostatic | 9dpa | 40.43720075 | 24.86615678 | 32.65167876 | -0.721627879 |
| homeostatic | 9dpa | 152.9915698 | 88.15581618 | 120.573693 | -0.788750983 |
| homeostatic | 9dpa | 998.1650638 | 601.7886247 | 799.9768443 | -0.730653381 |
| homeostatic | 9dpa | 72.76929683 | 26.30253213 | 49.53591448 | -1.457438602 |
| homeostatic | 9dpa | 306.0275827 | 124.9327522 | 215.4801674 | -1.291316215 |
| homeostatic | 9dpa | 0 | 24.32809891 | 12.16404946 | 6.993251994 |
| homeostatic | 9dpa | 48.75134608 | 75.5615896 | 62.15646784 | 0.626030744 |
| homeostatic | 9dpa | 448.2396089 | 338.6459543 | 393.4427816 | -0.407167644 |
| homeostatic | 9dpa | 71.70087127 | 0 | 35.85043563 | -8.694483685 |
| homeostatic | 9dpa | 94.20614085 | 47.47112365 | 70.83863225 | -0.989378836 |
| homeostatic | 9dpa | 55.04810442 | 22.13337442 | 38.59073942 | -1.302038718 |
| homeostatic | 9dpa | 41.62315622 | 21.244633 | 31.43389461 | -0.981336952 |

| | | | | | |
|---|---|---|---|---|---|
| homeostatic | 9dpa | 633.4849152 | 729.2953847 | 681.39015 | 0.206816214 |
| homeostatic | 9dpa | 1.803993399 | 33.57862879 | 17.6913111 | 4.177394879 |
| homeostatic | 9dpa | 30.0922567 | 10.32385342 | 20.20805506 | -1.543515005 |
| homeostatic | 9dpa | 48.02981688 | 10.55213549 | 29.29097618 | -2.177893186 |
| homeostatic | 9dpa | 76.54155709 | 49.35378644 | 62.94767176 | -0.647223979 |
| homeostatic | 9dpa | 52.53933157 | 30.8331578 | 41.68624469 | -0.770841657 |
| homeostatic | 9dpa | 536.5648028 | 652.5758911 | 594.570347 | 0.284496515 |
| homeostatic | 9dpa | 678.6942963 | 790.7803094 | 734.7373028 | 0.223029642 |
| homeostatic | 9dpa | 261.1266056 | 159.7321119 | 210.4293587 | -0.712044431 |
| homeostatic | 9dpa | 160.2001188 | 117.4162872 | 138.808203 | -0.450399053 |
| homeostatic | 9dpa | 0 | 76.27035557 | 38.13517778 | 8.642895645 |
| homeostatic | 9dpa | 69.57756475 | 0 | 34.78878237 | -8.651275894 |
| homeostatic | 9dpa | 97.6173858 | 36.12485773 | 66.87112176 | -1.443065802 |
| homeostatic | 9dpa | 231.212207 | 299.9682384 | 265.5902227 | 0.377075525 |
| homeostatic | 9dpa | 414.1861631 | 358.6050749 | 386.395619 | -0.215206961 |
| homeostatic | 9dpa | 162.4516723 | 117.6230849 | 140.0373786 | -0.463628763 |
| homeostatic | 9dpa | 55.78833734 | 37.25450267 | 46.52142001 | -0.57596959 |
| homeostatic | 9dpa | 9692.603139 | 11613.35545 | 10652.97929 | 0.260915508 |
| homeostatic | 9dpa | 35.26362545 | 109.7840436 | 72.52383453 | 1.636054464 |
| homeostatic | 9dpa | 99.95862636 | 131.0201943 | 115.4894103 | 0.397489856 |
| homeostatic | 9dpa | 633.9514889 | 770.4785657 | 702.2150273 | 0.279713923 |
| homeostatic | 9dpa | 440.702155 | 352.2936512 | 396.4979031 | -0.324224583 |
| homeostatic | 9dpa | 68.3972573 | 0 | 34.19862865 | -8.62671938 |
| homeostatic | 9dpa | 57.40668482 | 33.6527707 | 45.52972776 | -0.747512112 |
| homeostatic | 9dpa | 3948.992582 | 4768.106239 | 4358.549411 | 0.272235176 |
| homeostatic | 9dpa | 301.1969 | 202.0830227 | 251.6399614 | -0.574738015 |
| homeostatic | 9dpa | 716.2907205 | 491.3319835 | 603.811352 | -0.545377726 |
| homeostatic | 9dpa | 48.97710876 | 30.91528327 | 39.94619602 | -0.672650455 |
| homeostatic | 9dpa | 64.43461444 | 41.43585365 | 52.93523405 | -0.649735575 |
| homeostatic | 9dpa | 669.1440788 | 844.8722223 | 757.0081506 | 0.334581241 |
| homeostatic | 9dpa | 447.8369468 | 330.5310657 | 389.1840062 | -0.43745073 |
| homeostatic | 9dpa | 170.2192467 | 207.1386942 | 188.6789705 | 0.278520684 |
| homeostatic | 9dpa | 209.5953481 | 121.5322835 | 165.5638158 | -0.786976603 |
| homeostatic | 9dpa | 259.424888 | 348.7226525 | 304.0737702 | 0.425082813 |
| homeostatic | 9dpa | 66.85014736 | 39.28813745 | 53.0691424 | -0.764887582 |
| homeostatic | 9dpa | 468.6236522 | 343.2927015 | 405.9581769 | -0.45271601 |
| homeostatic | 9dpa | 110.2056457 | 156.7178576 | 133.4617516 | 0.508418004 |
| homeostatic | 9dpa | 911.8012602 | 769.0141069 | 840.4076835 | -0.24731186 |
| homeostatic | 9dpa | 535.8123976 | 385.535364 | 460.6738808 | -0.476738067 |
| homeostatic | 9dpa | 36.64586058 | 61.56615393 | 49.10600725 | 0.736884411 |
| homeostatic | 9dpa | 158.7188887 | 354.1481207 | 256.4335047 | 1.158340727 |
| homeostatic | 9dpa | 672.7268403 | 495.2682026 | 583.9975215 | -0.440318228 |
| homeostatic | 9dpa | 47.45912178 | 28.82110974 | 38.14011576 | -0.739260494 |
| homeostatic | 9dpa | 10.45642808 | 30.13491909 | 20.29567359 | 1.520007848 |
| homeostatic | 9dpa | 108.1789674 | 185.750592 | 146.9647797 | 0.781378581 |

| | | | | | |
|---|---|---|---|---|---|
| homeostatic | 9dpa | 411.9467306 | 498.64463 | 455.2956803 | 0.279581925 |
| homeostatic | 9dpa | 66.38720673 | 97.62373228 | 82.0054695 | 0.556727966 |
| homeostatic | 9dpa | 3720.13516 | 4146.044453 | 3933.089807 | 0.156372843 |
| homeostatic | 9dpa | 117.3849375 | 87.61308961 | 102.4990135 | -0.42321167 |
| homeostatic | 9dpa | 91.15853716 | 63.6241925 | 77.39136483 | -0.51631256 |
| homeostatic | 9dpa | 52.84796787 | 8.591630904 | 30.71979939 | -2.629879926 |
| homeostatic | 9dpa | 147.1746203 | 210.2485216 | 178.711571 | 0.514936241 |
| homeostatic | 9dpa | 28.71639629 | 50.92660482 | 39.82150056 | 0.831762872 |
| homeostatic | 9dpa | 311.9901646 | 246.2966461 | 279.1434054 | -0.333909879 |
| homeostatic | 9dpa | 239.3918933 | 169.6788321 | 204.5353627 | -0.498979371 |
| homeostatic | 9dpa | 54.38526831 | 19.95622938 | 37.17074885 | -1.425536769 |
| homeostatic | 9dpa | 50.75955454 | 92.16218519 | 71.46086987 | 0.853020015 |
| homeostatic | 9dpa | 101.0753907 | 60.85886363 | 80.96712715 | -0.735689148 |
| homeostatic | 9dpa | 3370.537659 | 4423.877746 | 3897.207703 | 0.392745988 |
| homeostatic | 9dpa | 249.3936394 | 307.4271768 | 278.4104081 | 0.295619656 |
| homeostatic | 9dpa | 215.5375278 | 136.5815397 | 176.0595337 | -0.66283449 |
| homeostatic | 9dpa | 35.59704235 | 13.98961652 | 24.79332943 | -1.346654084 |
| homeostatic | 9dpa | 876.5819373 | 745.8415724 | 811.2117548 | -0.2334751 |
| homeostatic | 9dpa | 531.2046258 | 410.6361076 | 470.9203667 | -0.375012258 |
| homeostatic | 9dpa | 146.5375044 | 190.9652453 | 168.7513748 | 0.381686078 |
| homeostatic | 9dpa | 1328.897445 | 903.1113748 | 1116.00441 | -0.557972498 |
| homeostatic | 9dpa | 61.2806594 | 22.23475375 | 41.75770657 | -1.457709645 |
| homeostatic | 9dpa | 553.4635609 | 647.4669244 | 600.4652426 | 0.225114561 |
| homeostatic | 9dpa | 93.19308164 | 62.61898248 | 77.90603206 | -0.577699397 |
| homeostatic | 9dpa | 217.1693269 | 327.9784689 | 272.5738979 | 0.595927821 |
| homeostatic | 9dpa | 236.5411261 | 403.3184972 | 319.9298116 | 0.768296553 |
| homeostatic | 9dpa | 110.5797242 | 79.95530642 | 95.26751532 | -0.466580894 |
| homeostatic | 9dpa | 261.3086418 | 322.3453686 | 291.8270052 | 0.302673381 |
| homeostatic | 9dpa | 167.8682399 | 120.8436199 | 144.3559299 | -0.485603399 |
| homeostatic | 9dpa | 151.334918 | 76.31265764 | 113.8237878 | -0.985329434 |
| homeostatic | 9dpa | 0 | 71.31785906 | 35.65892953 | 8.546270624 |
| homeostatic | 9dpa | 112.2212371 | 56.41975521 | 84.32049618 | -0.999662253 |
| homeostatic | 9dpa | 424.9941476 | 370.1962016 | 397.5951746 | -0.19955821 |
| homeostatic | 9dpa | 1450.718243 | 1644.132504 | 1547.425374 | 0.180588931 |
| homeostatic | 9dpa | 0 | 71.55200824 | 35.77600412 | 8.55094826 |
| homeostatic | 9dpa | 226.3809922 | 93.17350151 | 159.7772468 | -1.283932177 |
| homeostatic | 9dpa | 937.1493075 | 749.8664564 | 843.5078819 | -0.323016662 |
| homeostatic | 9dpa | 26.42539731 | 4.651832581 | 15.53861495 | -2.532792186 |
| homeostatic | 9dpa | 36.83205496 | 106.080342 | 71.45619846 | 1.530134853 |
| homeostatic | 9dpa | 16.90953011 | 237.5816882 | 127.2456092 | 3.813452232 |
| homeostatic | 9dpa | 151.2737432 | 117.9708266 | 134.6222849 | -0.350575501 |
| homeostatic | 9dpa | 1127.783959 | 517.5006835 | 822.6423214 | -1.125033173 |
| homeostatic | 9dpa | 493.1634532 | 669.7993732 | 581.4814132 | 0.440681119 |
| homeostatic | 9dpa | 625.2134608 | 514.560635 | 569.8870479 | -0.279879232 |
| homeostatic | 9dpa | 69.30350232 | 0 | 34.65175116 | -8.645448634 |

| | | | | | |
|---|---|---|---|---|---|
| homeostatic | 9dpa | 390.2408481 | 515.4055455 | 452.8231968 | 0.403028388 |
| homeostatic | 9dpa | 82.52094206 | 31.60959875 | 57.06527041 | -1.387069309 |
| homeostatic | 9dpa | 0 | 72.64502456 | 36.32251228 | 8.572827112 |
| homeostatic | 9dpa | 424.0948569 | 363.8688705 | 393.9818637 | -0.224984664 |
| homeostatic | 9dpa | 75.27055915 | 4.508097971 | 39.88932856 | -4.024638679 |
| homeostatic | 9dpa | 792.1111662 | 653.0606026 | 722.5858844 | -0.278914408 |
| homeostatic | 9dpa | 1.818818723 | 29.98361114 | 15.90121493 | 4.041458475 |
| homeostatic | 9dpa | 0 | 76.11618081 | 38.05809041 | 8.639779105 |
| homeostatic | 9dpa | 34.03558482 | 16.22176828 | 25.12867655 | -1.080830084 |
| homeostatic | 9dpa | 102.0568041 | 72.58750894 | 87.32215652 | -0.486488089 |
| homeostatic | 9dpa | 430.011996 | 527.201468 | 478.606732 | 0.290939951 |
| homeostatic | 9dpa | 100.3632612 | 24.01457527 | 62.18891825 | -2.068597653 |
| homeostatic | 9dpa | 66.66951513 | 0 | 33.33475757 | -8.589725597 |
| homeostatic | 9dpa | 617.5975033 | 456.5645423 | 537.0810228 | -0.433820665 |
| homeostatic | 9dpa | 314.055313 | 230.1131847 | 272.0842489 | -0.449687178 |
| homeostatic | 9dpa | 68.66338434 | 0 | 34.33169217 | -8.63202811 |
| homeostatic | 9dpa | 677.6049551 | 976.573228 | 827.0890915 | 0.526838311 |
| homeostatic | 9dpa | 85.40364683 | 112.9752654 | 99.18945612 | 0.395823335 |
| homeostatic | 9dpa | 146.2692737 | 109.1870478 | 127.7281607 | -0.427306095 |
| homeostatic | 9dpa | 1135.402694 | 538.3151296 | 836.8589119 | -1.077433538 |
| homeostatic | 9dpa | 193.8551637 | 84.52142084 | 139.1882923 | -1.192782579 |
| homeostatic | 9dpa | 48.54875188 | 86.71404307 | 67.63139747 | 0.824954053 |
| homeostatic | 9dpa | 0 | 71.53234842 | 35.76617421 | 8.550501906 |
| homeostatic | 9dpa | 418.6046044 | 484.7076732 | 451.6561388 | 0.214770676 |
| homeostatic | 9dpa | 134.7784049 | 89.71867388 | 112.2485394 | -0.572488415 |
| homeostatic | 9dpa | 2622.371697 | 3673.487489 | 3147.929593 | 0.486203607 |
| homeostatic | 9dpa | 68.30215979 | 0 | 34.1510799 | -8.624498274 |
| homeostatic | 9dpa | 95.65289279 | 35.11373207 | 65.38331243 | -1.441535336 |
| homeostatic | 9dpa | 51.75301575 | 30.63379662 | 41.19340618 | -0.760382801 |
| homeostatic | 9dpa | 43.86532825 | 83.03238097 | 63.44885461 | 0.929747044 |
| homeostatic | 9dpa | 58.83848597 | 36.87980388 | 47.85914493 | -0.681487778 |
| homeostatic | 9dpa | 251.8846942 | 327.9578342 | 289.9212642 | 0.384226521 |
| homeostatic | 9dpa | 589.9926537 | 921.1755163 | 755.584085 | 0.642793287 |
| homeostatic | 9dpa | 334.180139 | 130.3947842 | 232.2874616 | -1.354447496 |
| homeostatic | 9dpa | 40.34729889 | 14.0492457 | 27.19827229 | -1.516104466 |
| homeostatic | 9dpa | 256.7364573 | 331.1695679 | 293.9530126 | 0.368473232 |
| homeostatic | 9dpa | 26.712855 | 65.19250627 | 45.95268063 | 1.285027591 |
| homeostatic | 9dpa | 199.6560293 | 252.4497676 | 226.0528985 | 0.340764455 |
| homeostatic | 9dpa | 3220.963775 | 3939.088225 | 3580.026 | 0.290581954 |
| homeostatic | 9dpa | 0 | 74.62456815 | 37.31228407 | 8.611251517 |
| homeostatic | 9dpa | 1313.988693 | 1670.898414 | 1492.443553 | 0.347121377 |
| homeostatic | 9dpa | 97.07484128 | 72.10976066 | 84.59230097 | -0.433884384 |
| homeostatic | 9dpa | 476.4202775 | 362.8402818 | 419.6302797 | -0.394029542 |
| homeostatic | 9dpa | 1438.588146 | 969.4487815 | 1204.018464 | -0.569728952 |
| homeostatic | 9dpa | 20.02124633 | 37.81289353 | 28.91706993 | 0.931261958 |

| | | | | | |
|---|---|---|---|---|---|
| homeostatic | 9dpa | 56.84945092 | 19.02791906 | 37.93868499 | -1.589307973 |
| homeostatic | 9dpa | 254.7351599 | 338.8962837 | 296.8157218 | 0.408066842 |
| homeostatic | 9dpa | 538.4858816 | 376.0174824 | 457.251682 | -0.51657501 |
| homeostatic | 9dpa | 132.3601498 | 91.66033907 | 112.0102444 | -0.526547478 |
| homeostatic | 9dpa | 170.7476194 | 127.0589658 | 148.9032926 | -0.42769332 |
| homeostatic | 9dpa | 354.6764726 | 291.1077229 | 322.8920977 | -0.289917996 |
| homeostatic | 9dpa | 67.21037882 | 0 | 33.60518941 | -8.601281016 |
| homeostatic | 9dpa | 35.10741901 | 122.325811 | 78.71661499 | 1.803989448 |
| homeostatic | 9dpa | 1659.712907 | 1298.317541 | 1479.015224 | -0.353599895 |
| homeostatic | 9dpa | 369.6731746 | 598.4554985 | 484.0643366 | 0.694362085 |
| homeostatic | 9dpa | 186.77418 | 231.4747769 | 209.1244785 | 0.315272657 |
| homeostatic | 9dpa | 96.68335481 | 49.10839639 | 72.8958756 | -0.988541521 |
| homeostatic | 9dpa | 2320.28664 | 2952.575896 | 2636.431268 | 0.34852079 |
| homeostatic | 9dpa | 40.27708723 | 147.0113805 | 93.64423387 | 1.869691309 |
| homeostatic | 9dpa | 96.06743412 | 70.94093609 | 83.50418511 | -0.423298542 |
| homeostatic | 9dpa | 40.97056669 | 66.23024286 | 53.60040477 | 0.686788528 |
| homeostatic | 9dpa | 847.6524092 | 1067.393665 | 957.523037 | 0.331450028 |
| homeostatic | 9dpa | 337.125141 | 590.7203465 | 463.9227438 | 0.809517432 |
| homeostatic | 9dpa | 66.83777437 | 32.66659766 | 49.75218602 | -1.039118102 |
| homeostatic | 9dpa | 6.340968393 | 62.04358814 | 34.19227827 | 3.292684053 |
| homeostatic | 9dpa | 128.9433932 | 69.9260674 | 99.43473029 | -0.888055878 |
| homeostatic | 9dpa | 528.736908 | 852.727158 | 690.732033 | 0.691017272 |
| homeostatic | 9dpa | 257.910057 | 177.5761887 | 217.7431228 | -0.533611246 |
| homeostatic | 9dpa | 51.18534311 | 26.74949855 | 38.96742083 | -0.923086919 |
| homeostatic | 9dpa | 169.7542838 | 137.475479 | 153.6148814 | -0.308972439 |
| homeostatic | 9dpa | 124.5432113 | 55.28005833 | 89.91163482 | -1.16337722 |
| homeostatic | 9dpa | 3000.159624 | 3897.586993 | 3448.873309 | 0.377344642 |
| homeostatic | 9dpa | 730.9904309 | 453.8661737 | 592.4283023 | -0.685445084 |
| homeostatic | 9dpa | 616.1965748 | 355.1672462 | 485.6819105 | -0.793695553 |
| homeostatic | 9dpa | 22659.47522 | 26073.63486 | 24366.55504 | 0.20251801 |
| homeostatic | 9dpa | 53.97203506 | 88.0509725 | 71.01150378 | 0.69676214 |
| homeostatic | 9dpa | 274.5470519 | 342.6712604 | 308.6091561 | 0.323837515 |
| homeostatic | 9dpa | 96.19337535 | 71.01314671 | 83.60326103 | -0.441175504 |
| homeostatic | 9dpa | 222.0038142 | 89.83343273 | 155.9186235 | -1.311754627 |
| homeostatic | 9dpa | 347.7903757 | 253.8856057 | 300.8379907 | -0.458353615 |
| homeostatic | 9dpa | 124.8789527 | 89.73599504 | 107.3074739 | -0.471925391 |
| homeostatic | 9dpa | 88.28107292 | 215.023348 | 151.6522105 | 1.281896492 |
| homeostatic | 9dpa | 66.37573771 | 0 | 33.18786885 | -8.583254122 |
| homeostatic | 9dpa | 0 | 23.0077647 | 11.50388235 | 6.912723702 |
| homeostatic | 9dpa | 291.65963 | 96.10243973 | 193.8810349 | -1.604788576 |
| homeostatic | 9dpa | 28.79839293 | 45.45650096 | 37.12744695 | 0.663031173 |
| homeostatic | 9dpa | 23.21704057 | 143.647057 | 83.43204877 | 2.628025422 |
| homeostatic | 9dpa | 1900.739575 | 1664.538725 | 1782.63915 | -0.19009854 |
| homeostatic | 9dpa | 66.016132 | 0 | 33.008066 | -8.575405084 |
| homeostatic | 9dpa | 45.55368805 | 26.53912213 | 36.04640509 | -0.780700806 |

| | | | | | |
|---|---|---|---|---|---|
| homeostatic | 9dpa | 933.4083076 | 695.3080825 | 814.3581951 | -0.424138392 |
| homeostatic | 9dpa | 39.78444361 | 19.0071805 | 29.39581205 | -1.068935226 |
| homeostatic | 9dpa | 238.2448438 | 286.9810723 | 262.6129581 | 0.270018844 |
| homeostatic | 9dpa | 130.8401058 | 163.7856873 | 147.3128966 | 0.329348122 |
| homeostatic | 9dpa | 271.4008495 | 348.4557082 | 309.9282789 | 0.35752297 |
| homeostatic | 9dpa | 56.88524255 | 83.05005069 | 69.96764662 | 0.552534203 |
| homeostatic | 9dpa | 852.7485693 | 755.2251398 | 803.9868546 | -0.175369166 |
| homeostatic | 9dpa | 335.4995729 | 412.4880468 | 373.9938098 | 0.303526388 |
| homeostatic | 9dpa | 3477.738055 | 3909.457455 | 3693.597755 | 0.169592895 |
| homeostatic | 9dpa | 232.0817987 | 126.3396181 | 179.2107084 | -0.883566041 |
| homeostatic | 9dpa | 55.68798409 | 99.26013976 | 77.47406192 | 0.826839835 |
| homeostatic | 9dpa | 57.20388292 | 20.77989732 | 38.99189012 | -1.478113185 |
| homeostatic | 9dpa | 197.3147702 | 133.0363594 | 165.1755648 | -0.560559838 |
| homeostatic | 9dpa | 905.4643175 | 1047.060765 | 976.2625413 | 0.209611806 |
| homeostatic | 9dpa | 0 | 72.10355724 | 36.05177862 | 8.561791722 |
| homeostatic | 9dpa | 4964.233012 | 2358.164788 | 3661.1989 | -1.073759437 |
| homeostatic | 9dpa | 195.3904755 | 159.3896167 | 177.3900461 | -0.290498626 |
| homeostatic | 9dpa | 52605.20034 | 64435.16589 | 58520.18311 | 0.292624552 |
| homeostatic | 9dpa | 451.5257711 | 560.8475243 | 506.1866477 | 0.315380506 |
| homeostatic | 9dpa | 125.6046884 | 88.79094946 | 107.1978189 | -0.495528439 |
| homeostatic | 9dpa | 10.6962398 | 52.47881421 | 31.587527 | 2.302813197 |
| homeostatic | 9dpa | 10.79467587 | 60.18824713 | 35.4914615 | 2.475455834 |
| homeostatic | 9dpa | 110.4548652 | 80.5160132 | 95.48543922 | -0.468237874 |
| homeostatic | 9dpa | 61.75938067 | 109.5324151 | 85.6458979 | 0.834105877 |
| homeostatic | 9dpa | 33.62593255 | 18.1791477 | 25.90254012 | -0.896727208 |
| homeostatic | 9dpa | 425.3607825 | 337.9279734 | 381.6443779 | -0.329471467 |
| homeostatic | 9dpa | 1151.691417 | 1299.919447 | 1225.805432 | 0.17629548 |
| homeostatic | 9dpa | 121.6420216 | 80.17191151 | 100.9069666 | -0.599426021 |
| homeostatic | 9dpa | 41.33698849 | 23.14244419 | 32.23971634 | -0.831165008 |
| homeostatic | 9dpa | 0 | 71.34952301 | 35.67476151 | 8.546289846 |
| homeostatic | 9dpa | 458.689131 | 519.1494273 | 488.9192792 | 0.18106649 |
| homeostatic | 9dpa | 64.59616072 | 0 | 32.29808036 | -8.544053151 |
| homeostatic | 9dpa | 22.34355404 | 37.58602504 | 29.96478954 | 0.758903984 |
| homeostatic | 9dpa | 52.44257743 | 29.88797119 | 41.16527431 | -0.825087035 |
| homeostatic | 9dpa | 26.47228559 | 41.07629067 | 33.77428813 | 0.644103538 |
| homeostatic | 9dpa | 15.38238516 | 45.92572884 | 30.654057 | 1.565656457 |
| homeostatic | 9dpa | 368.3151678 | 473.8911473 | 421.1031575 | 0.367025039 |
| homeostatic | 9dpa | 946.3860583 | 1116.359678 | 1031.372868 | 0.237726544 |
| homeostatic | 9dpa | 24.27117905 | 2.524653652 | 13.39791635 | -3.239606761 |
| homeostatic | 9dpa | 138.5954887 | 211.6977875 | 175.1466381 | 0.614009555 |
| homeostatic | 9dpa | 120.5157645 | 73.72570469 | 97.1207346 | -0.719244292 |
| homeostatic | 9dpa | 619.7995366 | 436.7495899 | 528.2745633 | -0.50739078 |
| homeostatic | 9dpa | 1382.040891 | 1812.069674 | 1597.055283 | 0.391046159 |
| homeostatic | 9dpa | 171.6705953 | 122.4810453 | 147.0758203 | -0.484763631 |
| homeostatic | 9dpa | 186.6519944 | 223.6936001 | 205.1727973 | 0.263616144 |

| | | | | | |
|---|---|---|---|---|---|
| homeostatic | 9dpa | 64.25977514 | 121.7368749 | 92.99832503 | 0.915170599 |
| homeostatic | 9dpa | 79.82820521 | 55.91747398 | 67.8728396 | -0.518139445 |
| homeostatic | 9dpa | 0 | 21.70620958 | 10.85310479 | 6.829038272 |
| homeostatic | 9dpa | 178.926604 | 250.9463176 | 214.9364608 | 0.4840048 |
| homeostatic | 9dpa | 2112.419893 | 2591.531422 | 2351.975657 | 0.294155328 |
| homeostatic | 9dpa | 258.7506578 | 545.6857207 | 402.2181893 | 1.076665087 |
| homeostatic | 9dpa | 908.1278967 | 1105.653416 | 1006.890656 | 0.286376214 |
| homeostatic | 9dpa | 0 | 70.27012838 | 35.13506419 | 8.524373944 |
| homeostatic | 9dpa | 96.40332831 | 63.05827666 | 79.73080248 | -0.622659034 |
| homeostatic | 9dpa | 713.9286261 | 601.0322958 | 657.4804609 | -0.247322623 |
| homeostatic | 9dpa | 227.4599648 | 186.7150712 | 207.087518 | -0.289093177 |
| homeostatic | 9dpa | 36.21640985 | 17.99823011 | 27.10731998 | -0.998499347 |
| homeostatic | 9dpa | 199.2262527 | 341.7945165 | 270.5103846 | 0.778989269 |
| homeostatic | 9dpa | 441.5739153 | 572.2311716 | 506.9025435 | 0.37850998 |
| homeostatic | 9dpa | 256.68409 | 486.1294169 | 371.4067535 | 0.920578116 |
| homeostatic | 9dpa | 360.1168484 | 270.0519373 | 315.0843929 | -0.420576849 |
| homeostatic | 9dpa | 201.0822932 | 126.613672 | 163.8479826 | -0.66430206 |
| homeostatic | 9dpa | 679.3166755 | 519.8425781 | 599.5796268 | -0.388583001 |
| homeostatic | 9dpa | 63.32722834 | 0 | 31.66361417 | -8.515627953 |
| homeostatic | 9dpa | 117.3442234 | 281.7774971 | 199.5608602 | 1.266128688 |
| homeostatic | 9dpa | 98.27234706 | 72.68735531 | 85.47985118 | -0.422269214 |
| homeostatic | 9dpa | 19.11507905 | 35.59915142 | 27.35711524 | 0.899253624 |
| homeostatic | 9dpa | 2796.273247 | 3202.322625 | 2999.297936 | 0.196458038 |
| homeostatic | 9dpa | 0 | 69.56140403 | 34.78070201 | 8.509742573 |
| homeostatic | 9dpa | 24.33755064 | 45.02992061 | 34.68373562 | 0.890388473 |
| homeostatic | 9dpa | 121.8725025 | 62.39634971 | 92.1344261 | -0.97271528 |
| homeostatic | 9dpa | 426.334562 | 291.748792 | 359.041677 | -0.54635415 |
| homeostatic | 9dpa | 37.24719361 | 92.86739788 | 65.05729574 | 1.314175971 |
| homeostatic | 9dpa | 226.5902571 | 117.7966534 | 172.1934552 | -0.942789341 |
| homeostatic | 9dpa | 62.92600284 | 0 | 31.46300142 | -8.506520147 |
| homeostatic | 9dpa | 128.1046883 | 271.3419445 | 199.7233164 | 1.085248494 |
| homeostatic | 9dpa | 125.0918815 | 198.8460349 | 161.9689582 | 0.662034401 |
| homeostatic | 9dpa | 0 | 69.27096258 | 34.63548129 | 8.50373136 |
| homeostatic | 9dpa | 45.0615465 | 21.02490881 | 33.04322765 | -1.111334439 |
| homeostatic | 9dpa | 270.5788069 | 328.2792523 | 299.4290296 | 0.280030226 |
| homeostatic | 9dpa | 126.0455848 | 86.9238876 | 106.4847362 | -0.542836781 |
| homeostatic | 9dpa | 241.3244311 | 178.8852531 | 210.1048421 | -0.439600346 |
| homeostatic | 9dpa | 29.93869427 | 12.8216445 | 21.38016939 | -1.211750171 |
| homeostatic | 9dpa | 578.5260564 | 691.9662866 | 635.2461715 | 0.256457212 |
| homeostatic | 9dpa | 222.1982869 | 133.5891641 | 177.8937255 | -0.734990335 |
| homeostatic | 9dpa | 2.07864997 | 29.06053336 | 15.56959166 | 3.806195444 |
| homeostatic | 9dpa | 4.49047675 | 41.28402641 | 22.88725158 | 3.182433159 |
| homeostatic | 9dpa | 240.7149624 | 324.3916569 | 282.5533096 | 0.42786972 |
| homeostatic | 9dpa | 766.2374313 | 1020.889342 | 893.5633868 | 0.415262291 |
| homeostatic | 9dpa | 4.714683558 | 85.38362956 | 45.04915656 | 4.186466578 |

| | | | | | |
|---|---|---|---|---|---|
| homeostatic | 9dpa | 786.2344486 | 956.7287961 | 871.4816223 | 0.285824851 |
| homeostatic | 9dpa | 0 | 68.01092074 | 34.00546037 | 8.477604393 |
| homeostatic | 9dpa | 534.6135705 | 58.48083123 | 296.5472009 | -3.193967433 |
| homeostatic | 9dpa | 0 | 68.75560791 | 34.37780395 | 8.492968832 |
| homeostatic | 9dpa | 30.35139043 | 54.43606589 | 42.39372816 | 0.85079153 |
| homeostatic | 9dpa | 6.826481145 | 56.3608466 | 31.59366387 | 3.041552999 |
| homeostatic | 9dpa | 92.09250815 | 34.29484064 | 63.19367439 | -1.433008722 |
| homeostatic | 9dpa | 187.2456488 | 111.9804609 | 149.6130549 | -0.747937861 |
| homeostatic | 9dpa | 91.80692744 | 48.58820739 | 70.19756742 | -0.920700687 |
| homeostatic | 9dpa | 191.2642184 | 154.2898807 | 172.7770496 | -0.31156515 |
| homeostatic | 9dpa | 94.17752518 | 62.76370415 | 78.47061467 | -0.593444497 |
| homeostatic | 9dpa | 44.4156845 | 98.53510661 | 71.47539555 | 1.153390522 |
| homeostatic | 9dpa | 1983.09303 | 2907.861003 | 2445.477016 | 0.551916258 |
| homeostatic | 9dpa | 1158.170367 | 2029.385233 | 1593.7778 | 0.809384903 |
| homeostatic | 9dpa | 0 | 22.27034847 | 11.13517424 | 6.867007497 |
| homeostatic | 9dpa | 0 | 22.27034847 | 11.13517424 | 6.867007497 |
| homeostatic | 9dpa | 0 | 22.27034847 | 11.13517424 | 6.867007497 |
| homeostatic | 9dpa | 0 | 22.27034847 | 11.13517424 | 6.867007497 |
| homeostatic | 9dpa | 0 | 22.27034847 | 11.13517424 | 6.867007497 |
| homeostatic | 9dpa | 61.79818721 | 0 | 30.89909361 | -8.480164407 |
| homeostatic | 9dpa | 1815.66927 | 2486.952926 | 2151.311098 | 0.454299925 |
| homeostatic | 9dpa | 50.00592849 | 26.56750506 | 38.28671677 | -0.930176298 |
| homeostatic | 9dpa | 603.1140513 | 716.1005031 | 659.6072772 | 0.250583054 |
| homeostatic | 9dpa | 8511.362543 | 9816.435149 | 9163.898846 | 0.205803653 |
| homeostatic | 9dpa | 0 | 67.88679494 | 33.94339747 | 8.474906366 |
| homeostatic | 9dpa | 61.53786763 | 0 | 30.76893381 | -8.474349361 |
| homeostatic | 9dpa | 297.4126702 | 214.1257973 | 255.7692338 | -0.476125927 |
| homeostatic | 9dpa | 510.9972488 | 316.0836855 | 413.5404671 | -0.692989523 |
| homeostatic | 9dpa | 313.1586686 | 540.7448703 | 426.9517694 | 0.78849751 |
| homeostatic | 9dpa | 61.17738334 | 0 | 30.58869167 | -8.465690493 |
| homeostatic | 9dpa | 262.7885946 | 368.1267337 | 315.4576642 | 0.483488225 |
| homeostatic | 9dpa | 177.1425008 | 252.9950556 | 215.0687782 | 0.514239783 |
| homeostatic | 9dpa | 53.53997246 | 74.03007295 | 63.7850227 | 0.467301124 |
| homeostatic | 9dpa | 331.500887 | 267.2819268 | 299.3914069 | -0.310874278 |
| homeostatic | 9dpa | 191.2876714 | 232.0901232 | 211.6888973 | 0.277944244 |
| homeostatic | 9dpa | 173.2318977 | 79.34677329 | 126.2893355 | -1.119988513 |
| homeostatic | 9dpa | 369.1165772 | 464.9037698 | 417.0101735 | 0.335295825 |
| homeostatic | 9dpa | 104.3265977 | 77.08913577 | 90.70786676 | -0.438670987 |
| homeostatic | 9dpa | 60.86722816 | 0 | 30.43361408 | -8.458516249 |
| homeostatic | 9dpa | 863.7790946 | 1039.714056 | 951.7465754 | 0.26647504 |
| homeostatic | 9dpa | 794.1689783 | 998.7706987 | 896.4698385 | 0.332567022 |
| homeostatic | 9dpa | 716.781588 | 923.5086624 | 820.1451252 | 0.367706865 |
| homeostatic | 9dpa | 203.1606339 | 72.57703843 | 137.8688362 | -1.489578135 |
| homeostatic | 9dpa | 44.31851454 | 72.14838211 | 58.23344832 | 0.702468052 |
| homeostatic | 9dpa | 126.1609138 | 206.1990942 | 166.180004 | 0.705923974 |

| | | | | | |
|---|---|---|---|---|---|
| homeostatic | 9dpa | 282.5347322 | 331.8196568 | 307.1771945 | 0.232970738 |
| homeostatic | 9dpa | 109.4690252 | 64.84391228 | 87.15646874 | -0.751725042 |
| homeostatic | 9dpa | 36.55541815 | 17.68724926 | 27.12133371 | -1.02371481 |
| homeostatic | 9dpa | 31.70925117 | 47.7499682 | 39.72960969 | 0.595962501 |
| homeostatic | 9dpa | 49.39758144 | 76.82407841 | 63.11082993 | 0.629741639 |
| homeostatic | 9dpa | 86.41732567 | 18.15963978 | 52.28848273 | -2.242714383 |
| homeostatic | 9dpa | 73.25616259 | 44.17692158 | 58.71654209 | -0.733492667 |
| homeostatic | 9dpa | 74.83565265 | 105.8779335 | 90.35679308 | 0.506955557 |
| homeostatic | 9dpa | 296.3884569 | 412.0273217 | 354.2078893 | 0.477912791 |
| homeostatic | 9dpa | 0 | 66.57692105 | 33.28846052 | 8.446517844 |
| homeostatic | 9dpa | 227.106762 | 43.9341671 | 135.5204646 | -2.370799099 |
| homeostatic | 9dpa | 25.30920731 | 49.34508341 | 37.32714536 | 0.963015235 |
| homeostatic | 9dpa | 647.2151912 | 425.0154593 | 536.1153253 | -0.60824287 |
| homeostatic | 9dpa | 777.4491082 | 596.6515794 | 687.0503438 | -0.384536862 |
| homeostatic | 9dpa | 529.3787742 | 673.8904708 | 601.6346225 | 0.349238632 |
| homeostatic | 9dpa | 182.9934252 | 221.9947592 | 202.4940922 | 0.282633246 |
| homeostatic | 9dpa | 702.1306952 | 864.790819 | 783.4607571 | 0.304103708 |
| homeostatic | 9dpa | 678.6468405 | 860.484119 | 769.5654798 | 0.344141423 |
| homeostatic | 9dpa | 8925.328031 | 10734.07072 | 9829.699375 | 0.266165068 |
| homeostatic | 9dpa | 321.7253639 | 458.6092569 | 390.1673104 | 0.510138215 |
| homeostatic | 9dpa | 0 | 66.35373905 | 33.17686952 | 8.441893037 |
| homeostatic | 9dpa | 36.11621743 | 22.80037523 | 29.45829633 | -0.660552947 |
| homeostatic | 9dpa | 136.0263233 | 106.2108436 | 121.1185834 | -0.367421363 |
| homeostatic | 9dpa | 247.424918 | 302.5430986 | 274.9840083 | 0.287573095 |
| homeostatic | 9dpa | 0 | 66.28531022 | 33.14265511 | 8.440391098 |
| homeostatic | 9dpa | 729.5393287 | 3485.804585 | 2107.671957 | 2.256588212 |
| homeostatic | 9dpa | 104.9112366 | 200.6266518 | 152.7689442 | 0.930896928 |
| homeostatic | 9dpa | 419.6775647 | 505.0868963 | 462.3822305 | 0.26869668 |
| homeostatic | 9dpa | 4.332330747 | 35.94412914 | 20.13822994 | 3.061395248 |
| homeostatic | 9dpa | 112.9483621 | 151.1762907 | 132.0623264 | 0.426041502 |
| homeostatic | 9dpa | 11.82602823 | 47.25189458 | 29.5389614 | 1.986665456 |
| homeostatic | 9dpa | 45.69966588 | 19.19600951 | 32.4478377 | -1.241665014 |
| homeostatic | 9dpa | 186.3258083 | 414.5429316 | 300.43437 | 1.154804405 |
| homeostatic | 9dpa | 76.06939873 | 102.3700747 | 89.21973673 | 0.424878191 |
| homeostatic | 9dpa | 59.86590747 | 0 | 29.93295374 | -8.434561715 |
| homeostatic | 9dpa | 5867.192254 | 7641.92771 | 6754.559982 | 0.381511926 |
| homeostatic | 9dpa | 77.80321414 | 112.8685409 | 95.33587753 | 0.530421314 |
| homeostatic | 9dpa | 2101.244183 | 1580.6461 | 1840.945142 | -0.41067652 |
| homeostatic | 9dpa | 0 | 65.75273061 | 32.87636531 | 8.42929962 |
| homeostatic | 9dpa | 0 | 65.70373902 | 32.85186951 | 8.427711237 |
| homeostatic | 9dpa | 170.3326267 | 113.7906072 | 142.0616169 | -0.586910497 |
| homeostatic | 9dpa | 459.9765619 | 527.9638385 | 493.9702002 | 0.195350029 |
| homeostatic | 9dpa | 44.75689652 | 28.39203667 | 36.57446659 | -0.663305208 |
| homeostatic | 9dpa | 547.0553242 | 794.3467565 | 670.7010404 | 0.537604195 |
| homeostatic | 9dpa | 269.0412612 | 197.8570144 | 233.4491378 | -0.446314683 |

| | | | | | |
|---|---|---|---|---|---|
| homeostatic | 9dpa | 59.48584958 | 0 | 29.74292479 | -8.425013257 |
| homeostatic | 9dpa | 178.8519302 | 126.8774385 | 152.8646844 | -0.505800738 |
| homeostatic | 9dpa | 1046.273232 | 748.1994276 | 897.2363299 | -0.484579756 |
| homeostatic | 9dpa | 52.85183773 | 35.25662641 | 44.05423207 | -0.597499085 |
| homeostatic | 9dpa | 2235.806093 | 2779.316367 | 2507.56123 | 0.314729536 |
| homeostatic | 9dpa | 111.9836492 | 83.42239497 | 97.70302209 | -0.431348108 |
| homeostatic | 9dpa | 0 | 65.34249854 | 32.67124927 | 8.419871092 |
| homeostatic | 9dpa | 1052.342162 | 1343.872301 | 1198.107231 | 0.351675674 |
| homeostatic | 9dpa | 141.6716702 | 182.7387942 | 162.2052322 | 0.376897805 |
| homeostatic | 9dpa | 2984.120056 | 3757.343043 | 3370.731549 | 0.332981866 |
| homeostatic | 9dpa | 68.63233469 | 35.04511637 | 51.83872553 | -0.956037515 |
| homeostatic | 9dpa | 30.0161894 | 14.2912919 | 22.15374065 | -1.060330941 |
| homeostatic | 9dpa | 229.139833 | 173.4459083 | 201.2928707 | -0.399236973 |
| homeostatic | 9dpa | 0 | 65.06041599 | 32.53020799 | 8.413799106 |
| homeostatic | 9dpa | 3363.919081 | 4020.802139 | 3692.36061 | 0.257873576 |
| homeostatic | 9dpa | 288.6075606 | 335.7049586 | 312.1562596 | 0.216699681 |
| homeostatic | 9dpa | 441.1544299 | 355.8764302 | 398.5154301 | -0.310627516 |
| homeostatic | 9dpa | 31.10144122 | 14.9333286 | 23.01738491 | -1.074393139 |
| homeostatic | 9dpa | 27.27158921 | 8.551403248 | 17.91149623 | -1.651576912 |
| homeostatic | 9dpa | 58.62770302 | 0 | 29.31385151 | -8.404181344 |
| homeostatic | 9dpa | 97.90887313 | 205.9927811 | 151.9508271 | 1.072374141 |
| homeostatic | 9dpa | 124.0862655 | 22.81439583 | 73.45033066 | -2.44096862 |
| homeostatic | 9dpa | 110.639504 | 288.3636863 | 199.5015952 | 1.380330373 |
| homeostatic | 9dpa | 118.5882208 | 21.35166374 | 69.96994225 | -2.48020424 |
| homeostatic | 9dpa | 1053.377271 | 862.3306794 | 957.853975 | -0.290721917 |
| homeostatic | 9dpa | 18.21457759 | 36.07797843 | 27.14627801 | 0.975292554 |
| homeostatic | 9dpa | 242.4508257 | 202.385799 | 222.4183123 | -0.270370863 |
| homeostatic | 9dpa | 927.8738675 | 802.6903413 | 865.2821044 | -0.213073583 |
| homeostatic | 9dpa | 1256.225828 | 961.3568315 | 1108.79133 | -0.385430765 |
| homeostatic | 9dpa | 181.068006 | 264.1249828 | 222.5964944 | 0.545321416 |
| homeostatic | 9dpa | 99.03752825 | 141.1851473 | 120.1113378 | 0.512102955 |
| homeostatic | 9dpa | 0 | 64.04119485 | 32.02059743 | 8.390316533 |
| homeostatic | 9dpa | 239.0484955 | 449.0637228 | 344.0561092 | 0.908029973 |
| homeostatic | 9dpa | 123.3970117 | 157.23958 | 140.3182958 | 0.354540205 |
| homeostatic | 9dpa | 8226.162603 | 9330.968621 | 8778.565612 | 0.18209903 |
| homeostatic | 9dpa | 66.27950572 | 170.9508202 | 118.615163 | 1.36548912 |
| homeostatic | 9dpa | 0 | 63.84828133 | 31.92414066 | 8.385999962 |
| homeostatic | 9dpa | 134.0316478 | 90.7858846 | 112.4087662 | -0.575377407 |
| homeostatic | 9dpa | 570.2793092 | 637.1165956 | 603.6979524 | 0.157877632 |
| homeostatic | 9dpa | 2049.910661 | 2984.183345 | 2517.047003 | 0.541269609 |
| homeostatic | 9dpa | 54.08586593 | 35.90808443 | 44.99697518 | -0.598578502 |
| homeostatic | 9dpa | 225.2343458 | 170.982108 | 198.1082269 | -0.400620747 |
| homeostatic | 9dpa | 40.61599398 | 20.87275877 | 30.74437638 | -0.962952596 |
| homeostatic | 9dpa | 0 | 63.61705609 | 31.80852805 | 8.380838989 |
| homeostatic | 9dpa | 22.84495336 | 74.54594191 | 48.69544763 | 1.7111111 |

| | | | | | |
|---|---|---|---|---|---|
| homeostatic | 9dpa | 5.522232916 | 60.94136241 | 33.23179766 | 3.472965257 |
| homeostatic | 9dpa | 177.0654281 | 241.0978875 | 209.0816578 | 0.449776034 |
| homeostatic | 9dpa | 2374.787737 | 2025.823018 | 2200.305377 | -0.230019525 |
| homeostatic | 9dpa | 909.859489 | 1161.619543 | 1035.739516 | 0.352872817 |
| homeostatic | 9dpa | 437.0981589 | 346.2957499 | 391.6969544 | -0.341356113 |
| homeostatic | 9dpa | 1354.035366 | 1666.131435 | 1510.0834 | 0.299381434 |
| homeostatic | 9dpa | 57.42582472 | 0 | 28.71291236 | -8.37450641 |
| homeostatic | 9dpa | 57.41631966 | 0 | 28.70815983 | -8.37397796 |
| homeostatic | 9dpa | 702.938284 | 545.6812433 | 624.3097636 | -0.368451071 |
| homeostatic | 9dpa | 126.4569401 | 101.8641997 | 114.1605699 | -0.32002468 |
| homeostatic | 9dpa | 56.14639985 | 3.506298422 | 29.82634913 | -3.955942812 |
| homeostatic | 9dpa | 69.55195528 | 32.25524549 | 50.90360039 | -1.101720867 |
| homeostatic | 9dpa | 0 | 62.98026866 | 31.49013433 | 8.366651632 |
| homeostatic | 9dpa | 0 | 62.92363894 | 31.46181947 | 8.365550234 |
| homeostatic | 9dpa | 5771.835012 | 4818.588432 | 5295.211722 | -0.260586284 |
| homeostatic | 9dpa | 11.53055635 | 36.51034952 | 24.02045294 | 1.652906356 |
| homeostatic | 9dpa | 197.4285576 | 140.3643826 | 168.8964701 | -0.496407345 |
| homeostatic | 9dpa | 80.84771072 | 41.06995491 | 60.95883282 | -0.974181822 |
| homeostatic | 9dpa | 887.6412392 | 1228.302488 | 1057.971863 | 0.468400364 |
| homeostatic | 9dpa | 189.0034772 | 137.9728059 | 163.4881416 | -0.462648753 |
| homeostatic | 9dpa | 0 | 62.70493132 | 31.35246566 | 8.360897439 |
| homeostatic | 9dpa | 56.90074161 | 0 | 28.45037081 | -8.361289986 |
| homeostatic | 9dpa | 449.9525524 | 602.6825072 | 526.3175298 | 0.422207001 |
| homeostatic | 9dpa | 77.59039198 | 119.6424639 | 98.61642791 | 0.61978137 |
| homeostatic | 9dpa | 127.9368111 | 81.74719773 | 104.8420044 | -0.640765712 |
| homeostatic | 9dpa | 56.69179266 | 0 | 28.34589633 | -8.355716276 |
| homeostatic | 9dpa | 1058.675901 | 1323.295395 | 1190.985648 | 0.32306556 |
| homeostatic | 9dpa | 100.8530512 | 40.18602747 | 70.51953932 | -1.320753462 |
| homeostatic | 9dpa | 318.2019898 | 265.9188286 | 292.0604092 | -0.266237586 |
| homeostatic | 9dpa | 3157.488038 | 3578.590033 | 3368.039036 | 0.18095776 |
| homeostatic | 9dpa | 93.68734509 | 36.95543191 | 65.3213885 | -1.341287363 |
| homeostatic | 9dpa | 77.55880725 | 41.69909658 | 59.62895192 | -0.893634535 |
| homeostatic | 9dpa | 58.61492741 | 97.99979117 | 78.30735929 | 0.743659735 |
| homeostatic | 9dpa | 7.17918766 | 31.19874194 | 19.1889648 | 2.101663728 |
| homeostatic | 9dpa | 164.9859735 | 111.8568756 | 138.4214245 | -0.555597615 |
| homeostatic | 9dpa | 56.42637821 | 0 | 28.2131891 | -8.348828103 |
| homeostatic | 9dpa | 718.0799728 | 623.1065559 | 670.5932644 | -0.20888702 |
| homeostatic | 9dpa | 56.36356586 | 0 | 28.18178293 | -8.347302514 |
| homeostatic | 9dpa | 76.03066977 | 52.9613148 | 64.49599229 | -0.541125645 |
| homeostatic | 9dpa | 13.0601385 | 127.4484449 | 70.25429169 | 3.289317797 |
| homeostatic | 9dpa | 39.88923579 | 75.07967562 | 57.4844557 | 0.914042278 |
| homeostatic | 9dpa | 618.7488843 | 376.089864 | 497.4193742 | -0.719891463 |
| homeostatic | 9dpa | 156.2319377 | 56.01940345 | 106.1256706 | -1.482052046 |
| homeostatic | 9dpa | 573.2214611 | 465.7888492 | 519.5051551 | -0.303696763 |
| homeostatic | 9dpa | 489.2095243 | 338.8909306 | 414.0502275 | -0.530170037 |

| | | | | | |
|---|---|---|---|---|---|
| homeostatic | 9dpa | 108.6552162 | 6.09141641 | 57.37331632 | -4.161476653 |
| homeostatic | 9dpa | 91.96327088 | 207.9671141 | 149.9651925 | 1.173672037 |
| homeostatic | 9dpa | 114.1597723 | 143.4658628 | 128.8128176 | 0.327045738 |
| homeostatic | 9dpa | 151.8160701 | 115.3082571 | 133.5621636 | -0.400083153 |
| homeostatic | 9dpa | 269.2656786 | 337.9379935 | 303.6018361 | 0.33141827 |
| homeostatic | 9dpa | 1898.033658 | 2679.605684 | 2288.819671 | 0.49817351 |
| homeostatic | 9dpa | 55.77866635 | 0 | 27.88933318 | -8.33252341 |
| homeostatic | 9dpa | 28.87957124 | 64.64187292 | 46.76072208 | 1.168171959 |
| homeostatic | 9dpa | 268.5716249 | 214.8468162 | 241.7092205 | -0.315454763 |
| homeostatic | 9dpa | 232.7940715 | 39.51800818 | 136.1560398 | -2.554785731 |
| homeostatic | 9dpa | 94.653785 | 39.75543293 | 67.20460896 | -1.258910052 |
| homeostatic | 9dpa | 865.5090034 | 708.9746679 | 787.2418356 | -0.287312817 |
| homeostatic | 9dpa | 1017.647267 | 1197.261575 | 1107.454421 | 0.234326312 |
| homeostatic | 9dpa | 593.1724102 | 683.9383317 | 638.5553709 | 0.206337133 |
| homeostatic | 9dpa | 3739.607898 | 5656.798584 | 4698.203241 | 0.597107227 |
| homeostatic | 9dpa | 1433.456951 | 983.056686 | 1208.256818 | -0.544817059 |
| homeostatic | 9dpa | 285.2011487 | 157.4400514 | 221.3206 | -0.859414315 |
| homeostatic | 9dpa | 19.95346157 | 39.56616922 | 29.75981539 | 0.973644066 |
| homeostatic | 9dpa | 310.2739358 | 260.4253766 | 285.3496562 | -0.247810087 |
| homeostatic | 9dpa | 411.5360028 | 284.959653 | 348.2478279 | -0.531464188 |
| homeostatic | 9dpa | 165.2406664 | 210.7974677 | 188.019067 | 0.343889729 |
| homeostatic | 9dpa | 482.3021324 | 562.6857881 | 522.4939602 | 0.221903419 |
| homeostatic | 9dpa | 0 | 61.00345338 | 30.50172669 | 8.320946763 |
| homeostatic | 9dpa | 721.8634822 | 831.6509541 | 776.7572181 | 0.205835563 |
| homeostatic | 9dpa | 55.25276032 | 0 | 27.62638016 | -8.318992774 |
| homeostatic | 9dpa | 258.0893214 | 154.1345129 | 206.1119171 | -0.744210785 |
| homeostatic | 9dpa | 55.24575739 | 0 | 27.6228787 | -8.318376353 |
| homeostatic | 9dpa | 497.9354695 | 444.7756648 | 471.3555672 | -0.15969004 |
| homeostatic | 9dpa | 531.2233993 | 636.1041587 | 583.663779 | 0.260424654 |
| homeostatic | 9dpa | 2005.474076 | 2394.577605 | 2200.025841 | 0.255616543 |
| homeostatic | 9dpa | 373.8337179 | 502.2592283 | 438.0464731 | 0.427294277 |
| homeostatic | 9dpa | 904.0610528 | 594.9001772 | 749.480615 | -0.604289925 |
| homeostatic | 9dpa | 741.578539 | 511.6531133 | 626.6158261 | -0.536844709 |
| homeostatic | 9dpa | 785.1851588 | 658.1780389 | 721.6815989 | -0.253821086 |
| homeostatic | 9dpa | 149.5031482 | 105.9665081 | 127.7348281 | -0.499039291 |
| homeostatic | 9dpa | 192.597434 | 265.7074742 | 229.1524541 | 0.464122101 |
| homeostatic | 9dpa | 23.2220973 | 40.73301808 | 31.97755769 | 0.800762475 |
| homeostatic | 9dpa | 77.77568838 | 57.81545945 | 67.79557391 | -0.430349224 |
| homeostatic | 9dpa | 143.9391825 | 107.6682179 | 125.8037002 | -0.419403377 |
| homeostatic | 9dpa | 7111.978785 | 8111.108351 | 7611.543568 | 0.189708781 |
| homeostatic | 9dpa | 54.33567932 | 35.73438911 | 45.03503421 | -0.600342942 |
| homeostatic | 9dpa | 1754.30527 | 1035.458509 | 1394.881889 | -0.761080595 |
| homeostatic | 9dpa | 40.9542065 | 21.18413684 | 31.06917167 | -0.937146983 |
| homeostatic | 9dpa | 81.77333577 | 28.76737625 | 55.27035601 | -1.506606406 |
| homeostatic | 9dpa | 1432.631762 | 1275.741037 | 1354.186399 | -0.166418397 |

| | | | | | |
|---|---|---|---|---|---|
| homeostatic | 9dpa | 0 | 60.22465811 | 30.11232905 | 8.302298601 |
| homeostatic | 9dpa | 22.85763472 | 127.4014561 | 75.12954538 | 2.482001086 |
| homeostatic | 9dpa | 22.85763472 | 127.4014561 | 75.12954538 | 2.482001086 |
| homeostatic | 9dpa | 22.85763472 | 127.4014561 | 75.12954538 | 2.482001086 |
| homeostatic | 9dpa | 108.6853256 | 84.89003271 | 96.78767916 | -0.350255235 |
| homeostatic | 9dpa | 54.61293804 | 0 | 27.30646902 | -8.301952694 |
| homeostatic | 9dpa | 54.56207631 | 0 | 27.28103816 | -8.300505354 |
| homeostatic | 9dpa | 493.4678375 | 618.8866612 | 556.1772494 | 0.323954651 |
| homeostatic | 9dpa | 0 | 60.10422439 | 30.05211219 | 8.299448598 |
| homeostatic | 9dpa | 20.25232927 | 73.2727719 | 46.76255058 | 1.851079916 |
| homeostatic | 9dpa | 0 | 60.05540373 | 30.02770187 | 8.297610959 |
| homeostatic | 9dpa | 1145.281155 | 991.4007602 | 1068.340958 | -0.208097305 |
| homeostatic | 9dpa | 229.017522 | 290.0465391 | 259.5320306 | 0.341667006 |
| homeostatic | 9dpa | 54.37682818 | 0 | 27.18841409 | -8.295519658 |
| homeostatic | 9dpa | 71.7829924 | 48.99372157 | 60.38835699 | -0.545957316 |
| homeostatic | 9dpa | 178.2590253 | 135.9300782 | 157.0945517 | -0.394950449 |
| homeostatic | 9dpa | 54.2337092 | 0 | 27.1168546 | -8.292094581 |
| homeostatic | 9dpa | 62.50765604 | 36.33704236 | 49.4223492 | -0.771667912 |
| homeostatic | 9dpa | 18.1187348 | 52.00658465 | 35.06265972 | 1.532637264 |
| homeostatic | 9dpa | 165.2786931 | 29.01843638 | 97.14856474 | -2.506083536 |
| homeostatic | 9dpa | 165.2786931 | 29.01843638 | 97.14856474 | -2.506083536 |
| homeostatic | 9dpa | 823.5699796 | 682.8676069 | 753.2187933 | -0.270629579 |
| homeostatic | 9dpa | 54.09867759 | 0 | 27.04933879 | -8.288308992 |
| homeostatic | 9dpa | 177.0946723 | 100.100087 | 138.5973796 | -0.82009387 |
| homeostatic | 9dpa | 333.5903036 | 229.500258 | 281.5452808 | -0.539447377 |
| homeostatic | 9dpa | 0 | 59.53836945 | 29.76918473 | 8.285599945 |
| homeostatic | 9dpa | 59.88435905 | 1.335732732 | 30.61004589 | -5.426050984 |
| homeostatic | 9dpa | 689.4818588 | 794.8890845 | 742.1854716 | 0.206171678 |
| homeostatic | 9dpa | 1676.062377 | 1146.578473 | 1411.320425 | -0.547745766 |
| homeostatic | 9dpa | 53.84670751 | 0 | 26.92335376 | -8.281720937 |
| homeostatic | 9dpa | 53.84670751 | 0 | 26.92335376 | -8.281720937 |
| homeostatic | 9dpa | 58.91148113 | 36.6895364 | 47.80050876 | -0.677908617 |
| homeostatic | 9dpa | 40.50098301 | 20.13783967 | 30.31941134 | -1.01144878 |
| homeostatic | 9dpa | 64.56370899 | 41.65476277 | 53.10923588 | -0.640926792 |
| homeostatic | 9dpa | 139.921117 | 85.60486381 | 112.7629904 | -0.714112243 |
| homeostatic | 9dpa | 73.96480184 | 108.0138071 | 90.98930448 | 0.553377586 |
| homeostatic | 9dpa | 0 | 59.10765825 | 29.55382912 | 8.275587159 |
| homeostatic | 9dpa | 53.64072364 | 0 | 26.82036182 | -8.275778831 |
| homeostatic | 9dpa | 53.62314736 | 0 | 26.81157368 | -8.27542255 |
| homeostatic | 9dpa | 78.85288396 | 102.4884466 | 90.67066528 | 0.381487471 |
| homeostatic | 9dpa | 230.2878153 | 308.7295214 | 269.5086683 | 0.424395284 |
| homeostatic | 9dpa | 329.5148915 | 264.5271277 | 297.0210096 | -0.319652678 |
| homeostatic | 9dpa | 6.557387315 | 59.02653315 | 32.79196023 | 3.168828946 |
| homeostatic | 9dpa | 56.44553388 | 29.92261492 | 43.1840744 | -0.929126848 |
| homeostatic | 9dpa | 16.43452745 | 42.86634195 | 29.6504347 | 1.375355142 |

| | | | | | |
|---|---|---|---|---|---|
| homeostatic | 9dpa | 32.20719796 | 65.95268526 | 49.07994161 | 1.03237372 |
| homeostatic | 9dpa | 977.221224 | 818.007039 | 897.6141315 | -0.259255334 |
| homeostatic | 9dpa | 364.1191422 | 293.3284077 | 328.723775 | -0.319746033 |
| homeostatic | 9dpa | 0 | 58.84487394 | 29.42243697 | 8.268626393 |
| homeostatic | 9dpa | 139.7443261 | 270.8437752 | 205.2940507 | 0.954537307 |
| homeostatic | 9dpa | 719.2029894 | 902.2952459 | 810.7491176 | 0.327302388 |
| homeostatic | 9dpa | 146.0528405 | 7.680463211 | 76.86665185 | -4.230463307 |
| homeostatic | 9dpa | 53.17100779 | 0 | 26.58550389 | -8.263250093 |
| homeostatic | 9dpa | 991.2157567 | 714.649793 | 852.9327749 | -0.472780016 |
| homeostatic | 9dpa | 211.7808919 | 319.8308083 | 265.8058501 | 0.598297742 |
| homeostatic | 9dpa | 53.10716006 | 0 | 26.55358003 | -8.261353672 |
| homeostatic | 9dpa | 26.67108256 | 74.10680066 | 50.38894161 | 1.47433399 |
| homeostatic | 9dpa | 1423.614664 | 1199.874587 | 1311.744625 | -0.246725941 |
| homeostatic | 9dpa | 0 | 58.46947896 | 29.23473948 | 8.259078996 |
| homeostatic | 9dpa | 322.6638614 | 249.2480421 | 285.9559518 | -0.366923627 |
| homeostatic | 9dpa | 360.8323264 | 289.6470285 | 325.2396775 | -0.319611964 |
| homeostatic | 9dpa | 65.30602047 | 103.8820406 | 84.59403054 | 0.677485689 |
| homeostatic | 9dpa | 0.779493739 | 89.56424535 | 45.17186955 | 6.844370708 |
| homeostatic | 9dpa | 471.5833918 | 317.1467373 | 394.3650645 | -0.572984435 |
| homeostatic | 9dpa | 346.7734288 | 256.8604958 | 301.8169623 | -0.438216331 |
| homeostatic | 9dpa | 469.6696177 | 570.5906842 | 520.1301509 | 0.28071731 |
| homeostatic | 9dpa | 172.7283595 | 132.8393953 | 152.7838774 | -0.382668774 |
| homeostatic | 9dpa | 8.577801575 | 42.65611492 | 25.61695825 | 2.313288612 |
| homeostatic | 9dpa | 220.9959686 | 318.9441809 | 269.9700747 | 0.532656062 |
| homeostatic | 9dpa | 879.3636694 | 587.8951139 | 733.6293917 | -0.580439615 |
| homeostatic | 9dpa | 52.72038339 | 0 | 26.36019169 | -8.250857846 |
| homeostatic | 9dpa | 1055.342743 | 1272.746078 | 1164.044411 | 0.272261417 |
| homeostatic | 9dpa | 0 | 58.04560629 | 29.02280315 | 8.249273442 |
| homeostatic | 9dpa | 1716.460868 | 1912.76337 | 1814.612119 | 0.153974737 |
| homeostatic | 9dpa | 0 | 57.99995742 | 28.99997871 | 8.247485203 |
| homeostatic | 9dpa | 38.26224159 | 5.303116321 | 21.78267896 | -2.835825399 |
| homeostatic | 9dpa | 66.83945541 | 95.54231728 | 81.19088634 | 0.52288623 |
| homeostatic | 9dpa | 61.6568018 | 120.0581995 | 90.85750067 | 0.962881926 |
| homeostatic | 9dpa | 49.37114517 | 97.1779182 | 73.27453169 | 0.970146937 |
| homeostatic | 9dpa | 21.78800601 | 36.44487952 | 29.11644277 | 0.721186368 |
| homeostatic | 9dpa | 1245.177348 | 1494.319979 | 1369.748664 | 0.264993064 |
| homeostatic | 9dpa | 131.772942 | 82.08161838 | 106.9272802 | -0.680306479 |
| homeostatic | 9dpa | 2114.732136 | 2756.705856 | 2435.718996 | 0.382758161 |
| homeostatic | 9dpa | 64.25559732 | 83.70800432 | 73.98180082 | 0.380988358 |
| homeostatic | 9dpa | 1637.624118 | 2267.297634 | 1952.460876 | 0.468902066 |
| homeostatic | 9dpa | 369.2460012 | 478.5480581 | 423.8970296 | 0.377506815 |
| homeostatic | 9dpa | 291.7920164 | 208.1539792 | 249.9729978 | -0.484492188 |
| homeostatic | 9dpa | 0 | 57.60232212 | 28.80116106 | 8.237837427 |
| homeostatic | 9dpa | 75.88951166 | 121.3321479 | 98.61082979 | 0.675185785 |
| homeostatic | 9dpa | 52.22503253 | 0 | 26.11251626 | -8.237188485 |

| | | | | | |
|---|---|---|---|---|---|
| homeostatic | 9dpa | 127.411773 | 97.70359774 | 112.5576854 | -0.392366879 |
| homeostatic | 9dpa | 284.74228 | 344.1529805 | 314.4476303 | 0.281191176 |
| homeostatic | 9dpa | 116.1854862 | 88.52434614 | 102.3549162 | -0.404340655 |
| homeostatic | 9dpa | 15.58311993 | 97.80998022 | 56.69655007 | 2.646016955 |
| homeostatic | 9dpa | 131.2073974 | 63.76848206 | 97.48793972 | -1.042534295 |
| homeostatic | 9dpa | 50.31748744 | 101.2962324 | 75.8068599 | 1.006519804 |
| homeostatic | 9dpa | 14.42814273 | 48.77564619 | 31.60189446 | 1.748726896 |
| homeostatic | 9dpa | 57.1016361 | 26.45369722 | 41.77766666 | -1.105133788 |
| homeostatic | 9dpa | 30.54178124 | 13.06652361 | 21.80415243 | -1.232979268 |
| homeostatic | 9dpa | 2450.420229 | 2117.416915 | 2283.918572 | -0.211003784 |
| homeostatic | 9dpa | 20.00060853 | 195.2322873 | 107.6164479 | 3.289657355 |
| homeostatic | 9dpa | 74.19303941 | 49.33562249 | 61.76433095 | -0.60054518 |
| homeostatic | 9dpa | 491.5579181 | 590.4531983 | 541.0055582 | 0.262154686 |
| homeostatic | 9dpa | 46.19791822 | 10.67583116 | 28.43687469 | -2.104340693 |
| homeostatic | 9dpa | 0 | 56.92133515 | 28.46066758 | 8.220427085 |
| homeostatic | 9dpa | 1571.638225 | 1962.923677 | 1767.280951 | 0.320148399 |
| homeostatic | 9dpa | 29.97000566 | 228.135425 | 129.0527153 | 2.929982671 |
| homeostatic | 9dpa | 0 | 56.87372255 | 28.43686127 | 8.219041715 |
| homeostatic | 9dpa | 4054.772125 | 3101.462854 | 3578.11749 | -0.386915431 |
| homeostatic | 9dpa | 51.51446983 | 0 | 25.75723492 | -8.217708758 |
| homeostatic | 9dpa | 408.3306904 | 547.5216917 | 477.926191 | 0.421130673 |
| homeostatic | 9dpa | 55.17439365 | 25.43525409 | 40.30482387 | -1.1248277 |
| homeostatic | 9dpa | 51.48013776 | 0 | 25.74006888 | -8.216748757 |
| homeostatic | 9dpa | 36.14419098 | 11.2759095 | 23.71005024 | -1.669537495 |
| homeostatic | 9dpa | 51.39508618 | 0 | 25.69754309 | -8.214559348 |
| homeostatic | 9dpa | 0 | 56.624799 | 28.3123995 | 8.213363444 |
| homeostatic | 9dpa | 5131.586088 | 4566.558601 | 4849.072345 | -0.168632139 |
| homeostatic | 9dpa | 182.3895336 | 69.50807163 | 125.9488026 | -1.384182976 |
| homeostatic | 9dpa | 397.9402684 | 469.7408839 | 433.8405761 | 0.236072867 |
| homeostatic | 9dpa | 29.19733224 | 46.2364091 | 37.71687067 | 0.65863619 |
| homeostatic | 9dpa | 51.27848754 | 0 | 25.63924377 | -8.210867299 |
| homeostatic | 9dpa | 0 | 56.4842105 | 28.24210525 | 8.209843547 |
| homeostatic | 9dpa | 0 | 56.45634756 | 28.22817378 | 8.209362517 |
| homeostatic | 9dpa | 51.24619635 | 0 | 25.62309817 | -8.209944536 |
| homeostatic | 9dpa | 45.01018015 | 22.09677735 | 33.55347875 | -1.020450233 |
| homeostatic | 9dpa | 0 | 23.08134488 | 11.54067244 | 6.917290898 |
| homeostatic | 9dpa | 1007.100916 | 776.1810321 | 891.6409739 | -0.376018209 |
| homeostatic | 9dpa | 399.1126359 | 248.743567 | 323.9281014 | -0.685546231 |
| homeostatic | 9dpa | 51.10084156 | 0 | 25.55042078 | -8.205918302 |
| homeostatic | 9dpa | 2623.052471 | 2958.590433 | 2790.821452 | 0.174511722 |
| homeostatic | 9dpa | 51.89582318 | 22.31859945 | 37.10721132 | -1.203016143 |
| homeostatic | 9dpa | 85.78174546 | 42.16417176 | 63.97295861 | -1.037819474 |
| homeostatic | 9dpa | 51.01432341 | 0 | 25.5071617 | -8.203655582 |
| homeostatic | 9dpa | 50.99616484 | 0 | 25.49808242 | -8.203129177 |
| homeostatic | 9dpa | 93.90953026 | 125.4916253 | 109.7005778 | 0.423958601 |

| | | | | | |
|---|---|---|---|---|---|
| homeostatic | 9dpa | 31.61494565 | 14.99149797 | 23.30322181 | -1.069859584 |
| homeostatic | 9dpa | 50.88872723 | 0 | 25.44436361 | -8.199865481 |
| homeostatic | 9dpa | 0 | 56.04999837 | 28.02499919 | 8.198727861 |
| homeostatic | 9dpa | 158.8623346 | 259.4021757 | 209.1322551 | 0.706926308 |
| homeostatic | 9dpa | 50.83273774 | 0 | 25.41636887 | -8.198382439 |
| homeostatic | 9dpa | 50.81934467 | 0 | 25.40967233 | -8.198183565 |
| homeostatic | 9dpa | 49.54190272 | 6.081711904 | 27.81180731 | -3.02809971 |
| homeostatic | 9dpa | 223.5025526 | 271.6148027 | 247.5586777 | 0.286435905 |
| homeostatic | 9dpa | 0 | 55.91135339 | 27.9556767 | 8.194496275 |
| homeostatic | 9dpa | 653.6749084 | 491.7493768 | 572.7121426 | -0.411818073 |
| homeostatic | 9dpa | 0 | 55.82211727 | 27.91105864 | 8.19296244 |
| homeostatic | 9dpa | 236.6063493 | 171.4203475 | 204.0133484 | -0.467129309 |
| homeostatic | 9dpa | 0 | 55.81591168 | 27.90795584 | 8.192316006 |
| homeostatic | 9dpa | 50.60228274 | 0 | 25.30114137 | -8.192022325 |
| homeostatic | 9dpa | 9.972466857 | 34.6367458 | 22.30460633 | 1.783871908 |
| homeostatic | 9dpa | 956.2404795 | 1198.856488 | 1077.548484 | 0.328261263 |
| homeostatic | 9dpa | 1123.513779 | 868.1185998 | 995.8161895 | -0.373685559 |
| homeostatic | 9dpa | 69.48495446 | 42.0227433 | 55.75384888 | -0.719472648 |
| homeostatic | 9dpa | 55.9963282 | 153.7358844 | 104.8661063 | 1.456413306 |
| homeostatic | 9dpa | 665.918185 | 588.9023623 | 627.4102736 | -0.17816352 |
| homeostatic | 9dpa | 163.8155928 | 210.5504686 | 187.1830307 | 0.366579517 |
| homeostatic | 9dpa | 660.6729733 | 1042.247472 | 851.4602227 | 0.658987498 |
| homeostatic | 9dpa | 50.28457162 | 0 | 25.14228581 | -8.182555665 |
| homeostatic | 9dpa | 38.95005217 | 93.83670486 | 66.39337851 | 1.268418002 |
| homeostatic | 9dpa | 24.02414409 | 45.19809438 | 34.61111923 | 0.909683797 |
| homeostatic | 9dpa | 197.2980864 | 133.9857755 | 165.641931 | -0.563554036 |
| homeostatic | 9dpa | 0 | 55.3295261 | 27.66476305 | 8.179418668 |
| homeostatic | 9dpa | 396.1719599 | 296.0896557 | 346.1308078 | -0.417994973 |
| homeostatic | 9dpa | 51.10269146 | 5.925546665 | 28.51411906 | -3.075510239 |
| homeostatic | 9dpa | 115.4524542 | 47.13797113 | 81.29521269 | -1.291192292 |
| homeostatic | 9dpa | 50.06999175 | 0 | 25.03499587 | -8.176448099 |
| homeostatic | 9dpa | 304.6622639 | 189.9121841 | 247.287224 | -0.684539491 |
| homeostatic | 9dpa | 41.13968676 | 25.42173567 | 33.28071122 | -0.701664141 |
| homeostatic | 9dpa | 49.92139214 | 0 | 24.96069607 | -8.172202076 |
| homeostatic | 9dpa | 49.90476285 | 0 | 24.95238142 | -8.17212064 |
| homeostatic | 9dpa | 50.6616943 | 82.2194328 | 66.44056355 | 0.697136405 |
| homeostatic | 9dpa | 66.0030722 | 42.29638996 | 54.14973108 | -0.654146636 |
| homeostatic | 9dpa | 123.5233049 | 254.7911528 | 189.1572289 | 1.042861215 |
| homeostatic | 9dpa | 61.52924211 | 44.24181969 | 52.8855309 | -0.487453946 |
| homeostatic | 9dpa | 49.81191891 | 0 | 24.90595945 | -8.169302505 |
| homeostatic | 9dpa | 49.81191891 | 0 | 24.90595945 | -8.169302505 |
| homeostatic | 9dpa | 23.60864607 | 70.62104132 | 47.1148437 | 1.583023795 |
| homeostatic | 9dpa | 67.34488218 | 40.65472094 | 53.99980156 | -0.733390849 |
| homeostatic | 9dpa | 49.76114945 | 0 | 24.88057472 | -8.167590234 |
| homeostatic | 9dpa | 44.56174069 | 28.70682096 | 36.63428082 | -0.630386161 |

| | | | | | |
|---|---|---|---|---|---|
| homeostatic | 9dpa | 80.90366595 | 8.127492006 | 44.51557898 | -3.31381358 |
| homeostatic | 9dpa | 115.3550157 | 85.32177701 | 100.3383964 | -0.436076754 |
| homeostatic | 9dpa | 75.29222186 | 165.4654031 | 120.3788125 | 1.131918469 |
| homeostatic | 9dpa | 49.64948774 | 0 | 24.82474387 | -8.164288949 |
| homeostatic | 9dpa | 516.1186221 | 360.4668159 | 438.292719 | -0.519332834 |
| homeostatic | 9dpa | 1502.163024 | 1157.039519 | 1329.601271 | -0.377533312 |
| homeostatic | 9dpa | 79.16351804 | 8.939851747 | 44.0516849 | -3.134304093 |
| homeostatic | 9dpa | 243.4020542 | 321.4961584 | 282.4491063 | 0.396647207 |
| homeostatic | 9dpa | 129.9549523 | 86.07005696 | 108.0125046 | -0.603137008 |
| homeostatic | 9dpa | 22.63352576 | 36.68333262 | 29.65842919 | 0.692757652 |
| homeostatic | 9dpa | 49.4021526 | 0 | 24.7010763 | -8.157338823 |
| homeostatic | 9dpa | 909.3400063 | 559.9632819 | 734.6516441 | -0.698909856 |
| homeostatic | 9dpa | 1846.851647 | 2509.588939 | 2178.220293 | 0.442988195 |
| homeostatic | 9dpa | 10.5723252 | 56.01104443 | 33.29168481 | 2.411276316 |
| homeostatic | 9dpa | 49.32159669 | 0 | 24.66079834 | -8.154797028 |
| homeostatic | 9dpa | 149.9155731 | 47.67726051 | 98.7964168 | -1.648534889 |
| homeostatic | 9dpa | 75.76529874 | 108.4397406 | 92.10251968 | 0.516505803 |
| homeostatic | 9dpa | 3.156988448 | 43.56055216 | 23.35877031 | 3.760493566 |
| homeostatic | 9dpa | 916.9574618 | 1495.505593 | 1206.231527 | 0.706285295 |
| homeostatic | 9dpa | 154.5882734 | 95.38225016 | 124.9852618 | -0.693510525 |
| homeostatic | 9dpa | 156.7648157 | 29.48695173 | 93.12588372 | -2.410534511 |
| homeostatic | 9dpa | 567.0601543 | 186.3423623 | 376.7012583 | -1.605374808 |
| homeostatic | 9dpa | 1881.773973 | 2139.014935 | 2010.394454 | 0.185378408 |
| homeostatic | 9dpa | 272.3852443 | 312.5708606 | 292.4780524 | 0.197248507 |
| homeostatic | 9dpa | 68.26780582 | 32.56258276 | 50.41519429 | -1.069831544 |
| homeostatic | 9dpa | 48.98316116 | 0 | 24.49158058 | -8.144896532 |
| homeostatic | 9dpa | 580.8099996 | 734.5511537 | 657.6805766 | 0.34029254 |
| homeostatic | 9dpa | 1722.367705 | 2184.394411 | 1953.381058 | 0.343270084 |
| homeostatic | 9dpa | 328.7201578 | 233.535676 | 281.1279169 | -0.491849356 |
| homeostatic | 9dpa | 0 | 53.85448099 | 26.9272405 | 8.140625984 |
| homeostatic | 9dpa | 0 | 53.80607707 | 26.90303854 | 8.139907328 |
| homeostatic | 9dpa | 48.83589018 | 0 | 24.41794509 | -8.140501799 |
| homeostatic | 9dpa | 159.8913971 | 198.4119222 | 179.1516597 | 0.312920751 |
| homeostatic | 9dpa | 48.76347799 | 0 | 24.38173899 | -8.138742833 |
| homeostatic | 9dpa | 58.24805258 | 40.7337303 | 49.49089144 | -0.507321179 |
| homeostatic | 9dpa | 1009.226756 | 1172.959848 | 1091.093302 | 0.219106321 |
| homeostatic | 9dpa | 649.9728129 | 1041.30566 | 845.6392364 | 0.679748741 |
| homeostatic | 9dpa | 800.3688584 | 691.2475499 | 745.8082041 | -0.211970467 |
| homeostatic | 9dpa | 48.66100755 | 0 | 24.33050377 | -8.135537042 |
| homeostatic | 9dpa | 48.65454241 | 0 | 24.32727121 | -8.135163797 |
| homeostatic | 9dpa | 127758.3911 | 146485.616 | 137122.0035 | 0.197354881 |
| homeostatic | 9dpa | 3528.547587 | 3867.908075 | 3698.227831 | 0.132731478 |
| homeostatic | 9dpa | 178.3952847 | 244.8525867 | 211.6239357 | 0.452370705 |
| homeostatic | 9dpa | 0 | 53.43405576 | 26.71702788 | 8.129195764 |
| homeostatic | 9dpa | 113.3866325 | 197.6390669 | 155.5128497 | 0.795839351 |

| | | | | | |
|---|---|---|---|---|---|
| homeostatic | 9dpa | 76.7309941 | 126.2976196 | 101.5143068 | 0.720493109 |
| homeostatic | 9dpa | 695.4998592 | 1120.419178 | 907.9595187 | 0.687303759 |
| homeostatic | 9dpa | 295.2693496 | 229.7011319 | 262.4852408 | -0.357736299 |
| homeostatic | 9dpa | 167.5556568 | 105.9322191 | 136.7439379 | -0.667974851 |
| homeostatic | 9dpa | 1083.518533 | 947.1851855 | 1015.351859 | -0.193112443 |
| homeostatic | 9dpa | 69.81837618 | 39.35490488 | 54.58664053 | -0.829120461 |
| homeostatic | 9dpa | 183.3272947 | 152.9095061 | 168.1184004 | -0.260544548 |
| homeostatic | 9dpa | 454.3196637 | 258.827925 | 356.5737943 | -0.812208569 |
| homeostatic | 9dpa | 119.996687 | 186.6315693 | 153.3141282 | 0.632527986 |
| homeostatic | 9dpa | 2284.606025 | 1963.168225 | 2123.887125 | -0.218703675 |
| homeostatic | 9dpa | 1257.672213 | 1497.106965 | 1377.389589 | 0.251630404 |
| homeostatic | 9dpa | 44.3789754 | 23.50677066 | 33.94287303 | -0.896999801 |
| homeostatic | 9dpa | 2.705990098 | 44.04842128 | 23.37720569 | 3.99922485 |
| homeostatic | 9dpa | 270.2059845 | 339.1187081 | 304.6623463 | 0.324403033 |
| homeostatic | 9dpa | 539.5352927 | 416.1240776 | 477.8296852 | -0.373433758 |
| homeostatic | 9dpa | 47.98886496 | 0 | 23.99443248 | -8.115171343 |
| homeostatic | 9dpa | 9210.41676 | 11151.27972 | 10180.84824 | 0.276062336 |
| homeostatic | 9dpa | 47.96106066 | 0 | 23.98053033 | -8.114739087 |
| homeostatic | 9dpa | 74.31608035 | 24.86668425 | 49.5913823 | -1.572193158 |
| homeostatic | 9dpa | 114.9278417 | 153.3420218 | 134.1349318 | 0.420929098 |
| homeostatic | 9dpa | 65.1904352 | 38.51116508 | 51.85080014 | -0.776244913 |
| homeostatic | 9dpa | 80.52111067 | 29.25386898 | 54.88748983 | -1.460644811 |
| homeostatic | 9dpa | 50637.14993 | 62692.76015 | 56664.95504 | 0.308133269 |
| homeostatic | 9dpa | 70.18549907 | 300.3343612 | 185.2599301 | 2.098064797 |
| homeostatic | 9dpa | 0 | 52.70803232 | 26.35401616 | 8.109329614 |
| homeostatic | 9dpa | 772.7780152 | 648.7481387 | 710.763077 | -0.252806983 |
| homeostatic | 9dpa | 32.25443335 | 58.36661293 | 45.31052314 | 0.844704761 |
| homeostatic | 9dpa | 47.78734124 | 0 | 23.89367062 | -8.109359292 |
| homeostatic | 9dpa | 86.76860276 | 112.2498621 | 99.50923244 | 0.374210219 |
| homeostatic | 9dpa | 185.2422259 | 127.0007009 | 156.1214634 | -0.537398747 |
| homeostatic | 9dpa | 185.4471065 | 221.2043864 | 203.3257465 | 0.260574503 |
| homeostatic | 9dpa | 0 | 52.62262149 | 26.31131075 | 8.107384014 |
| homeostatic | 9dpa | 47.74987004 | 0 | 23.87493502 | -8.107929241 |
| homeostatic | 9dpa | 350.4789499 | 473.8195305 | 412.1492402 | 0.43683454 |
| homeostatic | 9dpa | 450.8670123 | 87.50644012 | 269.1867262 | -2.36510956 |
| homeostatic | 9dpa | 49.02691488 | 23.44662488 | 36.23676988 | -1.060922724 |
| homeostatic | 9dpa | 379.6671327 | 297.5528287 | 338.6099807 | -0.356150458 |
| homeostatic | 9dpa | 89.22600444 | 115.8018401 | 102.5139223 | 0.380080398 |
| homeostatic | 9dpa | 0 | 52.44461733 | 26.22230867 | 8.102729385 |
| homeostatic | 9dpa | 50.86305918 | 34.07392187 | 42.46849052 | -0.577848292 |
| homeostatic | 9dpa | 51.20807324 | 24.23093071 | 37.71950198 | -1.095357603 |
| homeostatic | 9dpa | 55.126278 | 84.81554043 | 69.97090921 | 0.611787658 |
| homeostatic | 9dpa | 198.4460838 | 231.0178326 | 214.7319582 | 0.218779123 |
| homeostatic | 9dpa | 121.4179588 | 75.07996322 | 98.24896103 | -0.693520001 |
| homeostatic | 9dpa | 423.5471587 | 261.4535672 | 342.500363 | -0.695313455 |

| | | | | | |
|---|---|---|---|---|---|
| homeostatic | 9dpa | 53.8754208 | 86.19653349 | 70.03597714 | 0.677977806 |
| homeostatic | 9dpa | 5.269352212 | 79.52949702 | 42.39942462 | 3.923015277 |
| homeostatic | 9dpa | 81.91288672 | 60.56851244 | 71.24069958 | -0.453165752 |
| homeostatic | 9dpa | 110.5214793 | 168.8626269 | 139.6920531 | 0.617006412 |
| homeostatic | 9dpa | 39.71234838 | 73.92759495 | 56.81997166 | 0.893713758 |
| homeostatic | 9dpa | 165.2277856 | 200.5611043 | 182.8944449 | 0.278837522 |
| homeostatic | 9dpa | 217.5593277 | 279.4759579 | 248.5176428 | 0.364440031 |
| homeostatic | 9dpa | 47.2192785 | 0 | 23.60963925 | -8.091916166 |
| homeostatic | 9dpa | 0 | 52.01874941 | 26.0093747 | 8.090523663 |
| homeostatic | 9dpa | 113.0695751 | 81.01824717 | 97.04391114 | -0.469929907 |
| homeostatic | 9dpa | 67.27100765 | 39.48831765 | 53.37966265 | -0.772386594 |
| homeostatic | 9dpa | 47.17331807 | 0 | 23.58665904 | -8.090498478 |
| homeostatic | 9dpa | 343.6264083 | 285.7922722 | 314.7093402 | -0.272064983 |
| homeostatic | 9dpa | 0 | 51.93712418 | 25.96856209 | 8.088227048 |
| homeostatic | 9dpa | 1616.355452 | 1855.918115 | 1736.136783 | 0.200887319 |
| homeostatic | 9dpa | 326.0374944 | 212.1559324 | 269.0967134 | -0.622953117 |
| homeostatic | 9dpa | 223.8788969 | 294.4868546 | 259.1828757 | 0.402926437 |
| homeostatic | 9dpa | 46.98645855 | 0 | 23.49322928 | -8.084669288 |
| homeostatic | 9dpa | 681.9115519 | 556.3570376 | 619.1342947 | -0.294072132 |
| homeostatic | 9dpa | 161.5819429 | 332.736378 | 247.1591604 | 1.044702474 |
| homeostatic | 9dpa | 87.28027025 | 491.724938 | 289.5026041 | 2.494439283 |
| homeostatic | 9dpa | 94.9606251 | 136.9319156 | 115.9462703 | 0.530862056 |
| homeostatic | 9dpa | 207.348772 | 259.1222821 | 233.235527 | 0.3246602 |
| homeostatic | 9dpa | 40.11878627 | 95.69169849 | 67.90524238 | 1.249886593 |
| homeostatic | 9dpa | 46.8491525 | 0 | 23.42457625 | -8.080570192 |
| homeostatic | 9dpa | 1071.483215 | 612.821351 | 842.1522831 | -0.806434354 |
| homeostatic | 9dpa | 3.607986798 | 51.80716817 | 27.70757748 | 3.823129626 |
| homeostatic | 9dpa | 162.9967914 | 221.3845978 | 192.1906946 | 0.445143537 |
| homeostatic | 9dpa | 46.80495712 | 0 | 23.40247856 | -8.079154082 |
| homeostatic | 9dpa | 46.80495712 | 0 | 23.40247856 | -8.079154082 |
| homeostatic | 9dpa | 355.590018 | 20.61849977 | 188.1042589 | -4.108732212 |
| homeostatic | 9dpa | 39.24061155 | 24.8363245 | 32.03846803 | -0.664939668 |
| homeostatic | 9dpa | 69.10068022 | 307.1297353 | 188.1152077 | 2.152360033 |
| homeostatic | 9dpa | 655.9766291 | 566.325667 | 611.1511481 | -0.21344473 |
| homeostatic | 9dpa | 744.1056937 | 604.1019458 | 674.1038198 | -0.303169448 |
| homeostatic | 9dpa | 1065.993118 | 864.9614416 | 965.4772799 | -0.302436964 |
| homeostatic | 9dpa | 140.4072328 | 82.95675595 | 111.6819944 | -0.769194353 |
| homeostatic | 9dpa | 10.99537343 | 28.60793647 | 19.80165495 | 1.372246531 |
| homeostatic | 9dpa | 294.8612489 | 238.4155016 | 266.6383752 | -0.311137572 |
| homeostatic | 9dpa | 6473.455423 | 7582.303049 | 7027.879236 | 0.227978741 |
| homeostatic | 9dpa | 412.5579724 | 259.9681593 | 336.2630659 | -0.669831082 |
| homeostatic | 9dpa | 2022.701252 | 2347.721137 | 2185.211195 | 0.216236462 |
| homeostatic | 9dpa | 70.2029423 | 52.63952906 | 61.42123568 | -0.421945261 |
| homeostatic | 9dpa | 46.34452664 | 0 | 23.17226332 | -8.064993485 |
| homeostatic | 9dpa | 7.768001702 | 61.36323217 | 34.56561693 | 2.979474499 |

| | | | | | |
|---|---|---|---|---|---|
| homeostatic | 9dpa | 206.2955569 | 125.112957 | 165.7042569 | -0.716570459 |
| homeostatic | 9dpa | 142.871692 | 77.41549161 | 110.1435918 | -0.881539211 |
| homeostatic | 9dpa | 186.4312186 | 449.804764 | 318.1179913 | 1.271182881 |
| homeostatic | 9dpa | 70.1337181 | 38.198534 | 54.16612605 | -0.864854128 |
| homeostatic | 9dpa | 46.18638305 | 0 | 23.09319153 | -8.060072178 |
| homeostatic | 9dpa | 26.24059356 | 47.71802966 | 36.97931161 | 0.866142189 |
| homeostatic | 9dpa | 108.9181091 | 83.30434023 | 96.11122465 | -0.400515667 |
| homeostatic | 9dpa | 4.099675741 | 35.86024949 | 19.97996261 | 3.137593937 |
| homeostatic | 9dpa | 46.0843776 | 0 | 23.0421888 | -8.056941314 |
| homeostatic | 9dpa | 223.88507 | 109.7686091 | 166.8268396 | -1.0337533 |
| homeostatic | 9dpa | 46.07205793 | 0 | 23.03602896 | -8.056741371 |
| homeostatic | 9dpa | 1221.948083 | 1684.785163 | 1453.366623 | 0.46381612 |
| homeostatic | 9dpa | 43.47280811 | 28.78472301 | 36.12876556 | -0.597786421 |
| homeostatic | 9dpa | 543.8090207 | 388.8650611 | 466.3370409 | -0.484293999 |
| homeostatic | 9dpa | 33.41001964 | 83.39133939 | 58.40067951 | 1.325883259 |
| homeostatic | 9dpa | 242.188957 | 336.8430986 | 289.5160278 | 0.476064166 |
| homeostatic | 9dpa | 324.8176802 | 269.8650767 | 297.3413785 | -0.272842369 |
| homeostatic | 9dpa | 297.7692403 | 417.4910022 | 357.6301212 | 0.486086458 |
| homeostatic | 9dpa | 88.18629907 | 61.00203187 | 74.59416547 | -0.542985263 |
| homeostatic | 9dpa | 686.9365974 | 790.3812627 | 738.6589301 | 0.206638536 |
| homeostatic | 9dpa | 6.758327366 | 61.81983298 | 34.28908017 | 3.198242318 |
| homeostatic | 9dpa | 340.3766337 | 403.8899753 | 372.1333045 | 0.249528855 |
| homeostatic | 9dpa | 223.4521945 | 302.5837292 | 263.0179619 | 0.44038174 |
| homeostatic | 9dpa | 777.3655742 | 991.0048682 | 884.1852212 | 0.34796118 |
| homeostatic | 9dpa | 749.6346781 | 996.498785 | 873.0667316 | 0.411860982 |
| homeostatic | 9dpa | 45.75715696 | 0 | 22.87857848 | -8.04656366 |
| homeostatic | 9dpa | 45.7061026 | 0 | 22.8530513 | -8.044953829 |
| homeostatic | 9dpa | 3.060350756 | 47.66408411 | 25.36221744 | 3.973963989 |
| homeostatic | 9dpa | 45.68036088 | 0 | 22.84018044 | -8.044354358 |
| homeostatic | 9dpa | 46.83269871 | 3.339331831 | 25.08601527 | -3.761379503 |
| homeostatic | 9dpa | 449.6736609 | 342.0051835 | 395.8394222 | -0.398207034 |
| homeostatic | 9dpa | 71.44055542 | 121.6431625 | 96.54185898 | 0.765108132 |
| homeostatic | 9dpa | 0 | 50.29440688 | 25.14720344 | 8.042635896 |
| homeostatic | 9dpa | 74.79701252 | 40.76813668 | 57.7825746 | -0.881589878 |
| homeostatic | 9dpa | 3843.895726 | 3269.835023 | 3556.865374 | -0.233324482 |
| homeostatic | 9dpa | 967.9039887 | 1351.256517 | 1159.580253 | 0.481989819 |
| homeostatic | 9dpa | 0 | 50.25001424 | 25.12500712 | 8.041328385 |
| homeostatic | 9dpa | 1342.693128 | 1001.172181 | 1171.932654 | -0.424342056 |
| homeostatic | 9dpa | 477.9090143 | 651.902985 | 564.9059996 | 0.44810192 |
| homeostatic | 9dpa | 471.4388986 | 392.8360066 | 432.1374526 | -0.266120106 |
| homeostatic | 9dpa | 0 | 50.1223908 | 25.0611954 | 8.036675279 |
| homeostatic | 9dpa | 45.4548617 | 0 | 22.72743085 | -8.037214182 |
| homeostatic | 9dpa | 45.45065351 | 0 | 22.72532676 | -8.036789343 |
| homeostatic | 9dpa | 45.43664658 | 0 | 22.71832329 | -8.036686131 |
| homeostatic | 9dpa | 85.88090001 | 61.27456767 | 73.57773384 | -0.493056381 |

| | | | | | |
| --- | --- | --- | --- | --- | --- |
| homeostatic | 9dpa | 10.59465435 | 45.43572421 | 28.01518928 | 2.106911209 |
| homeostatic | 9dpa | 10.59465435 | 45.43572421 | 28.01518928 | 2.106911209 |
| homeostatic | 9dpa | 10.59465435 | 45.43572421 | 28.01518928 | 2.106911209 |
| homeostatic | 9dpa | 47.50390331 | 30.80260071 | 39.15325201 | -0.638351879 |
| homeostatic | 9dpa | 85.38459028 | 120.2097453 | 102.7971678 | 0.499736384 |
| homeostatic | 9dpa | 174.6694285 | 45.54556339 | 110.1074959 | -1.939504047 |
| homeostatic | 9dpa | 0 | 49.90533752 | 24.95266876 | 8.031617837 |
| homeostatic | 9dpa | 0 | 49.90010528 | 24.95005264 | 8.031220625 |
| homeostatic | 9dpa | 45.26386193 | 0 | 22.63193097 | -8.031184967 |
| homeostatic | 9dpa | 0 | 49.76339266 | 24.88169633 | 8.027113999 |
| homeostatic | 9dpa | 30.71024824 | 59.38084735 | 45.04554779 | 0.950940966 |
| homeostatic | 9dpa | 525.4513365 | 695.9953169 | 610.7233267 | 0.40406377 |
| homeostatic | 9dpa | 2221.54107 | 1842.238593 | 2031.889831 | -0.270934232 |
| homeostatic | 9dpa | 5.814658494 | 69.68935165 | 37.75200507 | 3.580598103 |
| homeostatic | 9dpa | 45.10440506 | 0 | 22.55220253 | -8.025802456 |
| homeostatic | 9dpa | 116.9368554 | 68.38319232 | 92.66002387 | -0.780558386 |
| homeostatic | 9dpa | 47.68096645 | 97.24911287 | 72.46503966 | 1.022365332 |
| homeostatic | 9dpa | 46.78172145 | 100.2191403 | 73.50043086 | 1.101618339 |
| homeostatic | 9dpa | 45.00776372 | 0 | 22.50388186 | -8.023101748 |
| homeostatic | 9dpa | 44.9870793 | 0 | 22.49353965 | -8.021930255 |
| homeostatic | 9dpa | 0 | 49.56168445 | 24.78084223 | 8.021023731 |
| homeostatic | 9dpa | 143.7616278 | 8.375697564 | 76.06866268 | -4.104636228 |
| homeostatic | 9dpa | 101.0716187 | 133.0438768 | 117.0577477 | 0.398736846 |
| homeostatic | 9dpa | 124.5165164 | 99.46348954 | 111.990003 | -0.323577987 |
| homeostatic | 9dpa | 334.1579388 | 394.6865205 | 364.4222296 | 0.246373837 |
| homeostatic | 9dpa | 497.9710254 | 381.2242103 | 439.5976178 | -0.38927403 |
| homeostatic | 9dpa | 47.47601424 | 19.40854056 | 33.4422774 | -1.270746888 |
| homeostatic | 9dpa | 197.799089 | 152.3861829 | 175.0926359 | -0.37962714 |
| homeostatic | 9dpa | 2667.593789 | 3240.997835 | 2954.295812 | 0.281508082 |
| homeostatic | 9dpa | 749.7052813 | 989.6828835 | 869.6940824 | 0.402447094 |
| homeostatic | 9dpa | 164.4763383 | 129.7413376 | 147.108838 | -0.334044504 |
| homeostatic | 9dpa | 63.52308729 | 15.13986409 | 39.33147569 | -2.059573065 |
| homeostatic | 9dpa | 61.35451203 | 82.35187111 | 71.85319157 | 0.43094012 |
| homeostatic | 9dpa | 514.1414964 | 675.506676 | 594.8240862 | 0.39483007 |
| homeostatic | 9dpa | 546.0528252 | 435.4048556 | 490.7288404 | -0.331147392 |
| homeostatic | 9dpa | 111.434751 | 81.1020817 | 96.26841635 | -0.462356831 |
| homeostatic | 9dpa | 94.38033173 | 6.177763887 | 50.27904781 | -3.908173094 |
| homeostatic | 9dpa | 146.5644372 | 93.96741458 | 120.2659259 | -0.651184121 |
| homeostatic | 9dpa | 64.40818252 | 45.66665445 | 55.03741848 | -0.509658023 |
| homeostatic | 9dpa | 1.614134854 | 80.30767691 | 40.96090588 | 5.642768971 |
| homeostatic | 9dpa | 226.4677233 | 187.8375859 | 207.1526546 | -0.272503618 |
| homeostatic | 9dpa | 60.981872 | 40.26650161 | 50.6241868 | -0.618486208 |
| homeostatic | 9dpa | 0 | 49.06029526 | 24.53014763 | 8.006068768 |
| homeostatic | 9dpa | 0 | 49.06029526 | 24.53014763 | 8.006068768 |
| homeostatic | 9dpa | 0 | 49.06029526 | 24.53014763 | 8.006068768 |

| | | | | | |
|---|---|---|---|---|---|
| homeostatic | 9dpa | 49.76903702 | 33.82310957 | 41.79607329 | -0.574449822 |
| homeostatic | 9dpa | 30.3333111 | 14.41097591 | 22.37214351 | -1.098532715 |
| homeostatic | 9dpa | 154.925877 | 191.2019133 | 173.0638952 | 0.295102319 |
| homeostatic | 9dpa | 27.32809106 | 0.667866366 | 13.99797871 | -5.244331469 |
| homeostatic | 9dpa | 76.00764027 | 5.175964338 | 40.5918023 | -3.845662286 |
| homeostatic | 9dpa | 0 | 48.90682679 | 24.4534134 | 8.001407402 |
| homeostatic | 9dpa | 71.03242883 | 125.4525381 | 98.24248347 | 0.823542573 |
| homeostatic | 9dpa | 107.3835324 | 36.95577747 | 72.16965491 | -1.546479475 |
| homeostatic | 9dpa | 51.14544436 | 110.6942963 | 80.91987032 | 1.116501963 |
| homeostatic | 9dpa | 44.31934188 | 0 | 22.15967094 | -8.000672848 |
| homeostatic | 9dpa | 3997.986062 | 4623.731645 | 4310.858854 | 0.210345761 |
| homeostatic | 9dpa | 357.0797513 | 269.9682681 | 313.5240097 | -0.407020026 |
| homeostatic | 9dpa | 252.5323518 | 197.5792222 | 225.055787 | -0.35875263 |
| homeostatic | 9dpa | 19.05819676 | 0 | 9.52909838 | -6.782855774 |
| homeostatic | 9dpa | 52.37473009 | 92.35256498 | 72.36364753 | 0.81696819 |
| homeostatic | 9dpa | 0 | 48.55749885 | 24.27874942 | 7.991097101 |
| homeostatic | 9dpa | 101.8142124 | 74.53138435 | 88.17279839 | -0.446181783 |
| homeostatic | 9dpa | 77.95840681 | 152.597632 | 115.2780194 | 0.970574848 |
| homeostatic | 9dpa | 6518.094482 | 7766.35982 | 7142.227151 | 0.253207636 |
| homeostatic | 9dpa | 373.7049416 | 280.2230849 | 326.9640132 | -0.409838248 |
| homeostatic | 9dpa | 134.4660393 | 314.2813812 | 224.3737102 | 1.226061148 |
| homeostatic | 9dpa | 89.79015691 | 49.22824278 | 69.50919985 | -0.870429529 |
| homeostatic | 9dpa | 360.0561572 | 191.0205478 | 275.5383525 | -0.91206063 |
| homeostatic | 9dpa | 0 | 48.45057814 | 24.22528907 | 7.98768476 |
| homeostatic | 9dpa | 698.5187312 | 520.2918385 | 609.4052849 | -0.426240297 |
| homeostatic | 9dpa | 43.90412334 | 0 | 21.95206167 | -7.986768535 |
| homeostatic | 9dpa | 203.7416355 | 164.0881939 | 183.9149147 | -0.315539173 |
| homeostatic | 9dpa | 128.4858538 | 26.03359154 | 77.25972267 | -2.300565323 |
| homeostatic | 9dpa | 145.4175123 | 187.7114308 | 166.5644715 | 0.364877328 |
| homeostatic | 9dpa | 309.9638062 | 263.255653 | 286.6097296 | -0.237306796 |
| homeostatic | 9dpa | 5374.35338 | 6430.700605 | 5902.526992 | 0.259085495 |
| homeostatic | 9dpa | 0 | 48.17150424 | 24.08575212 | 7.979635434 |
| homeostatic | 9dpa | 43.69467951 | 0 | 21.84733975 | -7.980186043 |
| homeostatic | 9dpa | 323.013181 | 230.5290723 | 276.7711267 | -0.490389116 |
| homeostatic | 9dpa | 367.4962699 | 304.6803059 | 336.0882879 | -0.277008325 |
| homeostatic | 9dpa | 43.64540582 | 0 | 21.82270291 | -7.978691551 |
| homeostatic | 9dpa | 147.440965 | 81.57251069 | 114.5067379 | -0.857569197 |
| homeostatic | 9dpa | 1137.691068 | 1394.237428 | 1265.964248 | 0.293172646 |
| homeostatic | 9dpa | 16.45047465 | 32.34347843 | 24.39697654 | 0.995434336 |
| homeostatic | 9dpa | 43.57993865 | 0 | 21.78996932 | -7.976495423 |
| homeostatic | 9dpa | 55.41005009 | 76.77984997 | 66.09495003 | 0.471572101 |
| homeostatic | 9dpa | 6364.474269 | 6937.164652 | 6650.81946 | 0.124631476 |
| homeostatic | 9dpa | 116.5579186 | 84.30276892 | 100.4303437 | -0.477610327 |
| homeostatic | 9dpa | 1601.007082 | 1877.664938 | 1739.33601 | 0.230441114 |
| homeostatic | 9dpa | 359.3691436 | 427.9939255 | 393.6815345 | 0.250428144 |

| | | | | | |
|---|---|---|---|---|---|
| homeostatic | 9dpa | 28445.15274 | 33748.74517 | 31096.94896 | 0.246714524 |
| homeostatic | 9dpa | 0 | 47.95547781 | 23.97773891 | 7.973636952 |
| homeostatic | 9dpa | 55.88772302 | 23.58607369 | 39.73689836 | -1.242754278 |
| homeostatic | 9dpa | 253.7915889 | 306.739498 | 280.2655434 | 0.269042893 |
| homeostatic | 9dpa | 369.9817922 | 420.9158752 | 395.4488337 | 0.190810093 |
| homeostatic | 9dpa | 1848.744068 | 3310.93448 | 2579.839274 | 0.840908715 |
| homeostatic | 9dpa | 49.60647269 | 13.7892329 | 31.6978528 | -1.846085904 |
| homeostatic | 9dpa | 43.31769149 | 0 | 21.65884575 | -7.967700558 |
| homeostatic | 9dpa | 43.29272227 | 0 | 21.64636113 | -7.96694236 |
| homeostatic | 9dpa | 43.29272227 | 0 | 21.64636113 | -7.96694236 |
| homeostatic | 9dpa | 184.1737783 | 135.4874797 | 159.830629 | -0.446021514 |
| homeostatic | 9dpa | 304.5670127 | 387.8043751 | 346.1856939 | 0.351316629 |
| homeostatic | 9dpa | 2.755840189 | 65.49355987 | 34.12470003 | 4.579108926 |
| homeostatic | 9dpa | 1204.616608 | 990.2112991 | 1097.413953 | -0.284310384 |
| homeostatic | 9dpa | 0 | 47.62340513 | 23.81170257 | 7.962928286 |
| homeostatic | 9dpa | 210.3531972 | 128.9069354 | 169.6300663 | -0.703998891 |
| homeostatic | 9dpa | 43.17970378 | 0 | 21.58985189 | -7.962931342 |
| homeostatic | 9dpa | 41.11856397 | 26.67162139 | 33.89509268 | -0.615466074 |
| homeostatic | 9dpa | 98.5886137 | 134.4371638 | 116.5128888 | 0.449463336 |
| homeostatic | 9dpa | 453.9401903 | 374.8802347 | 414.4102125 | -0.270924114 |
| homeostatic | 9dpa | 29.74985257 | 67.99200793 | 48.87093025 | 1.188938585 |
| homeostatic | 9dpa | 302.6964626 | 211.7810072 | 257.2387349 | -0.513570755 |
| homeostatic | 9dpa | 351.2778267 | 115.8788248 | 233.5783257 | -1.601503107 |
| homeostatic | 9dpa | 25.33931057 | 43.98041638 | 34.65986347 | 0.775610853 |
| homeostatic | 9dpa | 420.936629 | 337.9228288 | 379.4297289 | -0.317561678 |
| homeostatic | 9dpa | 132.0243235 | 161.4642358 | 146.7442797 | 0.290876349 |
| homeostatic | 9dpa | 42.97280867 | 0 | 21.48640433 | -7.956449702 |
| homeostatic | 9dpa | 61.041803 | 30.42431094 | 45.73305697 | -0.997472478 |
| homeostatic | 9dpa | 2787.322682 | 3844.506876 | 3315.914779 | 0.464194167 |
| homeostatic | 9dpa | 35.3577467 | 15.93040072 | 25.64407371 | -1.149317674 |
| homeostatic | 9dpa | 42.94554772 | 0 | 21.47277386 | -7.95516035 |
| homeostatic | 9dpa | 957.3092828 | 1165.207552 | 1061.258417 | 0.283388919 |
| homeostatic | 9dpa | 43.92966138 | 87.5864378 | 65.75804959 | 0.998983911 |
| homeostatic | 9dpa | 77.34959385 | 54.4769008 | 65.91324733 | -0.497084239 |
| homeostatic | 9dpa | 129.4063879 | 210.7634632 | 170.0849256 | 0.700930538 |
| homeostatic | 9dpa | 188.2997662 | 128.0521941 | 158.1759802 | -0.56440339 |
| homeostatic | 9dpa | 44.3207421 | 66.8709926 | 55.59586735 | 0.600865396 |
| homeostatic | 9dpa | 3.637637447 | 48.29682753 | 25.96723249 | 3.731134773 |
| homeostatic | 9dpa | 746.9417436 | 622.935227 | 684.9384853 | -0.257246689 |
| homeostatic | 9dpa | 45.26906436 | 5.074737934 | 25.17190115 | -3.138402258 |
| homeostatic | 9dpa | 37.52127153 | 24.59850173 | 31.05988663 | -0.615953834 |
| homeostatic | 9dpa | 42.72774848 | 0 | 21.36387424 | -7.947781618 |
| homeostatic | 9dpa | 37.87127733 | 110.1040955 | 73.98768644 | 1.54129618 |
| homeostatic | 9dpa | 42.70431605 | 0 | 21.35215803 | -7.947031112 |
| homeostatic | 9dpa | 119.7413719 | 93.55844874 | 106.6499103 | -0.359874667 |

| | | | | | |
|---|---|---|---|---|---|
| homeostatic | 9dpa | 134.7290696 | 180.2312877 | 157.4801786 | 0.420703921 |
| homeostatic | 9dpa | 189.1034433 | 128.0997098 | 158.6015766 | -0.568327005 |
| homeostatic | 9dpa | 51.96945522 | 111.0274222 | 81.49843871 | 1.090584772 |
| homeostatic | 9dpa | 42.53983925 | 0 | 21.26991963 | -7.941309399 |
| homeostatic | 9dpa | 178.5318648 | 134.3336348 | 156.4327498 | -0.418479843 |
| homeostatic | 9dpa | 10.00497953 | 45.70466834 | 27.85482393 | 2.195297682 |
| homeostatic | 9dpa | 467.2210892 | 307.3336786 | 387.2773839 | -0.607561669 |
| homeostatic | 9dpa | 0 | 46.84532402 | 23.42266201 | 7.939149347 |
| homeostatic | 9dpa | 42.46615388 | 0 | 21.23307694 | -7.939102524 |
| homeostatic | 9dpa | 42.44924581 | 0 | 21.2246229 | -7.93860601 |
| homeostatic | 9dpa | 42.46135577 | 0 | 21.23067789 | -7.938605534 |
| homeostatic | 9dpa | 254.1746156 | 164.297321 | 209.2359683 | -0.630599345 |
| homeostatic | 9dpa | 0 | 46.77999341 | 23.38999671 | 7.937829391 |
| homeostatic | 9dpa | 345.0579886 | 248.3926174 | 296.725303 | -0.477074722 |
| homeostatic | 9dpa | 21.46723834 | 37.68321277 | 29.57522556 | 0.821205038 |
| homeostatic | 9dpa | 17.98690908 | 57.25068376 | 37.61879642 | 1.66353241 |
| homeostatic | 9dpa | 0 | 46.73649157 | 23.36824578 | 7.936329325 |
| homeostatic | 9dpa | 128.2621269 | 68.53660978 | 98.39936835 | -0.896874287 |
| homeostatic | 9dpa | 311.7008227 | 248.5656919 | 280.1332573 | -0.326066144 |
| homeostatic | 9dpa | 715.4693047 | 508.3709518 | 611.9201283 | -0.49370791 |
| homeostatic | 9dpa | 82.71637712 | 48.52378982 | 65.62008347 | -0.778472168 |
| homeostatic | 9dpa | 474.7518791 | 379.6520977 | 427.2019884 | -0.320640476 |
| homeostatic | 9dpa | 42.30582093 | 0 | 21.15291046 | -7.933416852 |
| homeostatic | 9dpa | 56.578418 | 23.88309307 | 40.23075554 | -1.232965994 |
| homeostatic | 9dpa | 305.6186753 | 254.0553037 | 279.8369895 | -0.269314882 |
| homeostatic | 9dpa | 2767.208026 | 2091.723299 | 2429.465662 | -0.404275505 |
| homeostatic | 9dpa | 400.2050434 | 342.7828226 | 371.493933 | -0.224020492 |
| homeostatic | 9dpa | 41.49053232 | 61.16477291 | 51.32765262 | 0.542250089 |
| homeostatic | 9dpa | 115.6267614 | 172.0642288 | 143.8454951 | 0.571870261 |
| homeostatic | 9dpa | 639.7148795 | 723.0201331 | 681.3675063 | 0.175457929 |
| homeostatic | 9dpa | 0 | 46.55488257 | 23.27744129 | 7.930231544 |
| homeostatic | 9dpa | 0 | 46.55488257 | 23.27744129 | 7.930231544 |
| homeostatic | 9dpa | 180.4843836 | 134.9576172 | 157.7210004 | -0.41716506 |
| homeostatic | 9dpa | 989.1759247 | 645.1230042 | 817.1494645 | -0.617541931 |
| homeostatic | 9dpa | 42.20351118 | 0 | 21.10175559 | -7.930234434 |
| homeostatic | 9dpa | 700.217442 | 565.7223413 | 632.9698916 | -0.3062006 |
| homeostatic | 9dpa | 236.7490976 | 286.6715792 | 261.7103384 | 0.275698584 |
| homeostatic | 9dpa | 481.6165124 | 598.8901823 | 540.2533474 | 0.315792974 |
| homeostatic | 9dpa | 42.14025717 | 0 | 21.07012858 | -7.928092149 |
| homeostatic | 9dpa | 78.14498139 | 102.3840366 | 90.26450899 | 0.389160143 |
| homeostatic | 9dpa | 110.3902485 | 86.97223308 | 98.68124078 | -0.34850193 |
| homeostatic | 9dpa | 42.09109977 | 0 | 21.04554988 | -7.926431463 |
| homeostatic | 9dpa | 129.8661977 | 164.3133152 | 147.0897564 | 0.332795817 |
| homeostatic | 9dpa | 18.43473792 | 46.49104831 | 32.46289311 | 1.339916935 |
| homeostatic | 9dpa | 262.1468072 | 228.5272263 | 245.3370167 | -0.197681456 |

| | | | | | |
|---|---|---|---|---|---|
| homeostatic | 9dpa | 162.5389767 | 93.85642605 | 128.1977014 | -0.789622583 |
| homeostatic | 9dpa | 688.9000573 | 858.5522274 | 773.7261423 | 0.317072108 |
| homeostatic | 9dpa | 3129.985502 | 2480.223717 | 2805.104609 | -0.335173417 |
| homeostatic | 9dpa | 458.5701887 | 572.2817446 | 515.4259667 | 0.321758849 |
| homeostatic | 9dpa | 290.615091 | 179.4788787 | 235.0469848 | -0.700767997 |
| homeostatic | 9dpa | 70.08842308 | 28.62232398 | 49.35537353 | -1.294010477 |
| homeostatic | 9dpa | 88.22934222 | 39.71755907 | 63.97345064 | -1.159299993 |
| homeostatic | 9dpa | 3488.672492 | 2763.358439 | 3126.015465 | -0.33700391 |
| homeostatic | 9dpa | 91.4915459 | 128.6731101 | 110.082328 | 0.48373751 |
| homeostatic | 9dpa | 50.95325911 | 17.6901955 | 34.3217273 | -1.54517337 |
| homeostatic | 9dpa | 548.2861726 | 448.9648624 | 498.6255175 | -0.289086786 |
| homeostatic | 9dpa | 37.38204896 | 187.629093 | 112.505571 | 2.328695092 |
| homeostatic | 9dpa | 216.336539 | 177.7639166 | 197.0502278 | -0.286029335 |
| homeostatic | 9dpa | 56.19731311 | 21.51740009 | 38.8573566 | -1.386683925 |
| homeostatic | 9dpa | 0 | 46.05851318 | 23.02925659 | 7.914934264 |
| homeostatic | 9dpa | 2294.499133 | 1557.312201 | 1925.905667 | -0.558818433 |
| homeostatic | 9dpa | 57.99261823 | 76.78565472 | 67.38913647 | 0.404724499 |
| homeostatic | 9dpa | 195.8013915 | 240.6284746 | 218.214933 | 0.302257045 |
| homeostatic | 9dpa | 41.68862659 | 0 | 20.8443133 | -7.912511135 |
| homeostatic | 9dpa | 821.8394639 | 637.6697222 | 729.754593 | -0.367506796 |
| homeostatic | 9dpa | 7495.549902 | 8745.407199 | 8120.47855 | 0.222508688 |
| homeostatic | 9dpa | 667.7621318 | 774.0146224 | 720.8883771 | 0.213380777 |
| homeostatic | 9dpa | 41.64757394 | 0 | 20.82378697 | -7.910707484 |
| homeostatic | 9dpa | 161.3451328 | 301.303513 | 231.3243229 | 0.903682209 |
| homeostatic | 9dpa | 16.78743684 | 61.7371848 | 39.26231082 | 1.873104048 |
| homeostatic | 9dpa | 569.1647727 | 683.6135574 | 626.389165 | 0.267194617 |
| homeostatic | 9dpa | 1706.976902 | 2300.766505 | 2003.871703 | 0.430379578 |
| homeostatic | 9dpa | 31.19208893 | 7.617719337 | 19.40490413 | -2.027462128 |
| homeostatic | 9dpa | 177.7153981 | 222.9514308 | 200.3334145 | 0.325759325 |
| homeostatic | 9dpa | 733.7582048 | 597.5138461 | 665.6360254 | -0.295860506 |
| homeostatic | 9dpa | 0 | 45.79834864 | 22.89917432 | 7.907183509 |
| homeostatic | 9dpa | 0 | 45.78550415 | 22.89275208 | 7.906620357 |
| homeostatic | 9dpa | 34.17495156 | 12.174271 | 23.17461128 | -1.510843836 |
| homeostatic | 9dpa | 642.9830226 | 450.3625385 | 546.6727806 | -0.510253451 |
| homeostatic | 9dpa | 192.4143256 | 114.4542119 | 153.4342687 | -0.743100427 |
| homeostatic | 9dpa | 361.2059724 | 223.2131854 | 292.2095789 | -0.695286232 |
| homeostatic | 9dpa | 99.80885703 | 199.3316123 | 149.5702347 | 0.994110004 |
| homeostatic | 9dpa | 0 | 45.61800326 | 22.80900163 | 7.901095204 |
| homeostatic | 9dpa | 3082.107478 | 4144.410225 | 3613.258851 | 0.427145901 |
| homeostatic | 9dpa | 199.5776291 | 123.5459866 | 161.5618079 | -0.693936274 |
| homeostatic | 9dpa | 272.0243784 | 211.9646174 | 241.9944979 | -0.354361426 |
| homeostatic | 9dpa | 41.34424605 | 0 | 20.67212303 | -7.900212317 |
| homeostatic | 9dpa | 252.1156888 | 351.5109525 | 301.8133207 | 0.483809232 |
| homeostatic | 9dpa | 372.9972555 | 435.08529 | 404.0412728 | 0.225542585 |
| homeostatic | 9dpa | 87.50037136 | 54.06552304 | 70.7829472 | -0.702794311 |

| | | | | | |
|---|---|---|---|---|---|
| homeostatic | 9dpa | 86.75355355 | 111.4632357 | 99.10839464 | 0.361688697 |
| homeostatic | 9dpa | 1529.765365 | 2477.652005 | 2003.708685 | 0.695631603 |
| homeostatic | 9dpa | 2796.950773 | 3184.183207 | 2990.56699 | 0.187181322 |
| homeostatic | 9dpa | 0 | 45.45152218 | 22.72576109 | 7.895443795 |
| homeostatic | 9dpa | 95.93724306 | 129.6147232 | 112.7759831 | 0.437606226 |
| homeostatic | 9dpa | 1986.999308 | 2169.024068 | 2078.011688 | 0.124877566 |
| homeostatic | 9dpa | 403.3304751 | 307.8556151 | 355.5930451 | -0.38708168 |
| homeostatic | 9dpa | 53.34356269 | 980.0434246 | 516.6934937 | 4.199594564 |
| homeostatic | 9dpa | 91.7491467 | 144.2845031 | 118.0168249 | 0.654717606 |
| homeostatic | 9dpa | 510.9392075 | 670.6057593 | 590.7724834 | 0.393629877 |
| homeostatic | 9dpa | 1218.503086 | 1476.478043 | 1347.490564 | 0.278803246 |
| homeostatic | 9dpa | 2312.913178 | 1588.771425 | 1950.842301 | -0.542281462 |
| homeostatic | 9dpa | 60.8249921 | 33.59558769 | 47.21028989 | -0.870130134 |
| homeostatic | 9dpa | 77.23313968 | 12.76163763 | 44.99738865 | -2.593272677 |
| homeostatic | 9dpa | 73.59115439 | 25.96159709 | 49.77637574 | -1.500795711 |
| homeostatic | 9dpa | 885.2113929 | 650.1316741 | 767.6715335 | -0.446493886 |
| homeostatic | 9dpa | 1041.162614 | 849.517086 | 945.3398499 | -0.29460402 |
| homeostatic | 9dpa | 702.4564511 | 851.3089565 | 776.8827038 | 0.280500226 |
| homeostatic | 9dpa | 34.13173075 | 6.682304717 | 20.40701773 | -2.370613119 |
| homeostatic | 9dpa | 3038.948965 | 2153.888291 | 2596.418628 | -0.496602163 |
| homeostatic | 9dpa | 429.6750327 | 329.1390717 | 379.4070522 | -0.385938146 |
| homeostatic | 9dpa | 253.0506566 | 444.560371 | 348.8055138 | 0.813084319 |
| homeostatic | 9dpa | 40.94408686 | 0 | 20.47204343 | -7.886142001 |
| homeostatic | 9dpa | 203.6411128 | 168.7267892 | 186.183951 | -0.282124825 |
| homeostatic | 9dpa | 33.84075838 | 4.725647996 | 19.28320319 | -2.851863703 |
| homeostatic | 9dpa | 0 | 45.03009872 | 22.51504936 | 7.882670958 |
| homeostatic | 9dpa | 49.03334081 | 31.31358961 | 40.17346521 | -0.637332009 |
| homeostatic | 9dpa | 0 | 44.94610419 | 22.4730521 | 7.880569683 |
| homeostatic | 9dpa | 136.5321954 | 109.2812937 | 122.9067445 | -0.320460216 |
| homeostatic | 9dpa | 74.42007103 | 45.3279773 | 59.87402417 | -0.724844189 |
| homeostatic | 9dpa | 40.77440286 | 0 | 20.38720143 | -7.880194551 |
| homeostatic | 9dpa | 0 | 44.885378 | 22.442689 | 7.877950816 |
| homeostatic | 9dpa | 850.8711643 | 733.4441695 | 792.1576669 | -0.21259965 |
| homeostatic | 9dpa | 57.81926887 | 24.98572353 | 41.4024962 | -1.20919722 |
| homeostatic | 9dpa | 58.7697798 | 35.96592619 | 47.36785299 | -0.703897206 |
| homeostatic | 9dpa | 106.4369793 | 137.9281939 | 122.1825866 | 0.37839351 |
| homeostatic | 9dpa | 40.6944098 | 0 | 20.3472049 | -7.87767204 |
| homeostatic | 9dpa | 40.6944098 | 0 | 20.3472049 | -7.87767204 |
| homeostatic | 9dpa | 1312.367137 | 1559.192647 | 1435.779892 | 0.248573108 |
| homeostatic | 9dpa | 418.9925205 | 273.4109959 | 346.2017582 | -0.614571799 |
| homeostatic | 9dpa | 490.4530168 | 411.3472537 | 450.9001352 | -0.258761912 |
| homeostatic | 9dpa | 96.63746278 | 46.79131736 | 71.71439007 | -1.060938942 |
| homeostatic | 9dpa | 408.7152776 | 221.4729967 | 315.0941372 | -0.885210524 |
| homeostatic | 9dpa | 92.01032288 | 211.4668184 | 151.7385707 | 1.198693976 |
| homeostatic | 9dpa | 437.3261029 | 524.3697589 | 480.8479309 | 0.265942143 |

| | | | | | |
|---|---|---|---|---|---|
| homeostatic | 9dpa | 4.058985148 | 60.88426089 | 32.47162302 | 3.888923136 |
| homeostatic | 9dpa | 416.1657831 | 491.6517785 | 453.9087808 | 0.238136836 |
| homeostatic | 9dpa | 16346.43422 | 20261.50034 | 18303.96728 | 0.309770468 |
| homeostatic | 9dpa | 40.39242253 | 0 | 20.19621126 | -7.866626018 |
| homeostatic | 9dpa | 27.11913682 | 10.14211469 | 18.63062575 | -1.413260348 |
| homeostatic | 9dpa | 561.241248 | 638.3275753 | 599.7844116 | 0.1888997 |
| homeostatic | 9dpa | 115.9921034 | 81.44908773 | 98.72059557 | -0.523402641 |
| homeostatic | 9dpa | 535.1282726 | 775.7470932 | 655.4376829 | 0.536249922 |
| homeostatic | 9dpa | 0 | 44.44942614 | 22.22471307 | 7.86377482 |
| homeostatic | 9dpa | 1086.304799 | 829.1548721 | 957.7298357 | -0.390682178 |
| homeostatic | 9dpa | 659.3505062 | 532.1980072 | 595.7742567 | -0.306926679 |
| homeostatic | 9dpa | 266.1061922 | 185.8738112 | 225.9900017 | -0.52107083 |
| homeostatic | 9dpa | 97.18911752 | 66.04510185 | 81.61710968 | -0.551606331 |
| homeostatic | 9dpa | 1016.310055 | 1272.25312 | 1144.281587 | 0.324646532 |
| homeostatic | 9dpa | 17.40373985 | 148.126457 | 82.76509842 | 3.090690042 |
| homeostatic | 9dpa | 17.40373985 | 148.126457 | 82.76509842 | 3.090690042 |
| homeostatic | 9dpa | 46.38388741 | 15.2989232 | 30.84140531 | -1.598152996 |
| homeostatic | 9dpa | 1346.981161 | 1213.652487 | 1280.316824 | -0.152715691 |
| homeostatic | 9dpa | 18.86296368 | 0 | 9.431481842 | -6.768824599 |
| homeostatic | 9dpa | 40.14179481 | 0 | 20.07089741 | -7.858090898 |
| homeostatic | 9dpa | 40.08657642 | 0 | 20.04328821 | -7.85595292 |
| homeostatic | 9dpa | 115.7986243 | 68.43544362 | 92.11703394 | -0.759421656 |
| homeostatic | 9dpa | 0 | 44.11056356 | 22.05528178 | 7.852919096 |
| homeostatic | 9dpa | 1620.219529 | 1816.281495 | 1718.250512 | 0.166680437 |
| homeostatic | 9dpa | 300.6985841 | 244.966471 | 272.8325276 | -0.298836751 |
| homeostatic | 9dpa | 977.87794 | 840.5679909 | 909.2229654 | -0.216920456 |
| homeostatic | 9dpa | 39.95743243 | 0 | 19.97871621 | -7.850912365 |
| homeostatic | 9dpa | 574.6221111 | 471.4934791 | 523.0577951 | -0.285187871 |
| homeostatic | 9dpa | 1684.407942 | 2022.389411 | 1853.398676 | 0.263910403 |
| homeostatic | 9dpa | 1054.754188 | 1317.339537 | 1186.046863 | 0.320430011 |
| homeostatic | 9dpa | 643.6449778 | 503.3788494 | 573.5119136 | -0.354283157 |
| homeostatic | 9dpa | 39.85456814 | 0 | 19.92728407 | -7.847281208 |
| homeostatic | 9dpa | 0 | 43.90631131 | 21.95315565 | 7.845947852 |
| homeostatic | 9dpa | 39.80645737 | 0 | 19.90322869 | -7.845968266 |
| homeostatic | 9dpa | 154.5261606 | 117.146332 | 135.8362463 | -0.40266173 |
| homeostatic | 9dpa | 0 | 43.87014193 | 21.93507097 | 7.844944966 |
| homeostatic | 9dpa | 13.10058813 | 70.26516948 | 41.6828788 | 2.421294111 |
| homeostatic | 9dpa | 0 | 43.8100987 | 21.90504935 | 7.842647161 |
| homeostatic | 9dpa | 109.5221352 | 72.71880285 | 91.12046901 | -0.584067616 |
| homeostatic | 9dpa | 39.67921872 | 0 | 19.83960936 | -7.840831003 |
| homeostatic | 9dpa | 459.9634856 | 391.6491859 | 425.8063358 | -0.2355645 |
| homeostatic | 9dpa | 1384.374858 | 955.7125234 | 1170.043691 | -0.535900571 |
| homeostatic | 9dpa | 17.87650689 | 151.6935115 | 84.78500918 | 3.083724115 |
| homeostatic | 9dpa | 92.90700741 | 64.45276254 | 78.67988498 | -0.53564965 |
| homeostatic | 9dpa | 53.99499868 | 133.8714215 | 93.93321009 | 1.310136606 |

| | | | | | |
|---|---|---|---|---|---|
| homeostatic | 9dpa | 1599.204532 | 1304.938665 | 1452.071599 | -0.294675847 |
| homeostatic | 9dpa | 7841.172725 | 8680.742069 | 8260.957397 | 0.147144702 |
| homeostatic | 9dpa | 582.2657272 | 497.2677376 | 539.7667324 | -0.223881341 |
| homeostatic | 9dpa | 177.0564935 | 124.5222495 | 150.7893715 | -0.502777408 |
| homeostatic | 9dpa | 64.04140837 | 45.82314588 | 54.93227712 | -0.476927013 |
| homeostatic | 9dpa | 41.54298333 | 64.70343199 | 53.12320766 | 0.62581799 |
| homeostatic | 9dpa | 0 | 43.44762659 | 21.72381329 | 7.830856309 |
| homeostatic | 9dpa | 0 | 43.39765904 | 21.69882952 | 7.829320174 |
| homeostatic | 9dpa | 37.27162863 | 2.791899188 | 20.03176391 | -3.750356483 |
| homeostatic | 9dpa | 111.3952812 | 54.88079548 | 83.13803832 | -1.025532501 |
| homeostatic | 9dpa | 1062.082881 | 874.9496842 | 968.5162827 | -0.28159953 |
| homeostatic | 9dpa | 39.23373712 | 0 | 19.61686856 | -7.824899345 |
| homeostatic | 9dpa | 446.0565434 | 324.0079415 | 385.0322425 | -0.463129667 |
| homeostatic | 9dpa | 328.1060726 | 260.8408822 | 294.4734774 | -0.331899118 |
| homeostatic | 9dpa | 34.02847296 | 72.3607441 | 53.19460853 | 1.090211268 |
| homeostatic | 9dpa | 78.38365546 | 15.26029569 | 46.82197558 | -2.366005294 |
| homeostatic | 9dpa | 37.64058637 | 20.41898825 | 29.02978731 | -0.878969251 |
| homeostatic | 9dpa | 515.6102234 | 421.0958791 | 468.3530513 | -0.294741773 |
| homeostatic | 9dpa | 557.0475637 | 699.6097667 | 628.3286652 | 0.32882345 |
| homeostatic | 9dpa | 109.2013421 | 80.51571954 | 94.85853084 | -0.437789741 |
| homeostatic | 9dpa | 0 | 43.12021521 | 21.56010761 | 7.820452837 |
| homeostatic | 9dpa | 135.3853657 | 105.5402532 | 120.4628095 | -0.369430737 |
| homeostatic | 9dpa | 89.11251544 | 209.9022957 | 149.5074055 | 1.233245535 |
| homeostatic | 9dpa | 100.098972 | 23.43389223 | 61.76643213 | -2.086135574 |
| homeostatic | 9dpa | 311.0674453 | 395.2899501 | 353.1786977 | 0.342529171 |
| homeostatic | 9dpa | 225.075106 | 142.7323635 | 183.9037347 | -0.656307393 |
| homeostatic | 9dpa | 39.01724062 | 0 | 19.50862031 | -7.816936849 |
| homeostatic | 9dpa | 2457.841531 | 2733.89965 | 2595.870591 | 0.154717451 |
| homeostatic | 9dpa | 0 | 42.95892669 | 21.47946334 | 7.815137628 |
| homeostatic | 9dpa | 413.0619506 | 302.8228817 | 357.9424161 | -0.44633291 |
| homeostatic | 9dpa | 92.19724717 | 140.6807948 | 116.439021 | 0.608092358 |
| homeostatic | 9dpa | 1007.781713 | 855.6436582 | 931.7126855 | -0.238273191 |
| homeostatic | 9dpa | 38.92645261 | 0 | 19.46322631 | -7.813609129 |
| homeostatic | 9dpa | 713.9174515 | 915.3886448 | 814.6530482 | 0.357392248 |
| homeostatic | 9dpa | 33.23848338 | 92.7842735 | 63.01137844 | 1.486763107 |
| homeostatic | 9dpa | 226.5358714 | 291.1262301 | 258.8310507 | 0.361401456 |
| homeostatic | 9dpa | 33.14035963 | 15.85659578 | 24.4984777 | -1.07931419 |
| homeostatic | 9dpa | 138.8069231 | 99.73256352 | 119.2697433 | -0.487865524 |
| homeostatic | 9dpa | 0 | 42.72252569 | 21.36126284 | 7.806468921 |
| homeostatic | 9dpa | 131.7003434 | 105.2429636 | 118.4716535 | -0.312882352 |
| homeostatic | 9dpa | 0 | 42.66584279 | 21.3329214 | 7.804895823 |
| homeostatic | 9dpa | 1859.446792 | 1311.95122 | 1585.699006 | -0.503104439 |
| homeostatic | 9dpa | 55.9184717 | 111.0031503 | 83.46081101 | 0.990668621 |
| homeostatic | 9dpa | 0 | 42.59239211 | 21.29619605 | 7.802493697 |
| homeostatic | 9dpa | 38.64541048 | 0 | 19.32270524 | -7.803112675 |

| | | | | | |
|---|---|---|---|---|---|
| homeostatic | 9dpa | 1108.588028 | 786.8887732 | 947.7384008 | -0.493991777 |
| homeostatic | 9dpa | 38.639948 | 0 | 19.319974 | -7.803022146 |
| homeostatic | 9dpa | 2563.240694 | 3582.585227 | 3072.91296 | 0.483375171 |
| homeostatic | 9dpa | 38.64533091 | 0 | 19.32266545 | -7.802891788 |
| homeostatic | 9dpa | 6.506636829 | 28.8101897 | 17.65841327 | 2.143865313 |
| homeostatic | 9dpa | 51.68676779 | 96.15073268 | 73.91875023 | 0.896878527 |
| homeostatic | 9dpa | 38.61029736 | 0 | 19.30514868 | -7.801963 |
| homeostatic | 9dpa | 534.9239502 | 938.3229162 | 736.6234332 | 0.809911233 |
| homeostatic | 9dpa | 0 | 42.5667383 | 21.28336915 | 7.800965415 |
| homeostatic | 9dpa | 38.63698838 | 63.29671322 | 50.9668508 | 0.712366609 |
| homeostatic | 9dpa | 23.29319429 | 37.43085663 | 30.36202546 | 0.668205926 |
| homeostatic | 9dpa | 141.6981671 | 179.0493553 | 160.3737612 | 0.335793114 |
| homeostatic | 9dpa | 193.6634765 | 291.6632432 | 242.6633598 | 0.590604622 |
| homeostatic | 9dpa | 38.49796156 | 0 | 19.24898078 | -7.797662273 |
| homeostatic | 9dpa | 216.1649822 | 276.0047983 | 246.0848903 | 0.349217569 |
| homeostatic | 9dpa | 38.47692843 | 0 | 19.23846421 | -7.796474311 |
| homeostatic | 9dpa | 78.62693459 | 100.9834898 | 89.80521219 | 0.371926938 |
| homeostatic | 9dpa | 126.0563805 | 72.42414632 | 99.24026342 | -0.797215479 |
| homeostatic | 9dpa | 1070.169351 | 748.8211591 | 909.4952552 | -0.516235834 |
| homeostatic | 9dpa | 28877.65971 | 32428.19032 | 30652.92501 | 0.167444632 |
| homeostatic | 9dpa | 288.0666633 | 348.6474536 | 318.3570584 | 0.273171824 |
| homeostatic | 9dpa | 38.27044583 | 0 | 19.13522291 | -7.78920851 |
| homeostatic | 9dpa | 18.5438053 | 36.95172296 | 27.74776413 | 0.993631091 |
| homeostatic | 9dpa | 65.45889215 | 91.17549697 | 78.31719456 | 0.482156074 |
| homeostatic | 9dpa | 38.15539864 | 0 | 19.07769932 | -7.784658327 |
| homeostatic | 9dpa | 0 | 42.02779327 | 21.01389663 | 7.783544187 |
| homeostatic | 9dpa | 1822.058662 | 2024.467891 | 1923.263276 | 0.150871769 |
| homeostatic | 9dpa | 7.494182475 | 83.74636457 | 45.62027352 | 3.489012715 |
| homeostatic | 9dpa | 0 | 41.97519413 | 20.98759706 | 7.781055753 |
| homeostatic | 9dpa | 38.07658496 | 0 | 19.03829248 | -7.781282859 |
| homeostatic | 9dpa | 68.48387014 | 42.75239308 | 55.61813161 | -0.691907406 |
| homeostatic | 9dpa | 111.9386858 | 146.8612003 | 129.3999431 | 0.385487658 |
| homeostatic | 9dpa | 46.84076212 | 80.35501162 | 63.59788687 | 0.781250152 |
| homeostatic | 9dpa | 381.1223673 | 447.0762317 | 414.0992995 | 0.227948721 |
| homeostatic | 9dpa | 731.0881422 | 453.2479315 | 592.1680368 | -0.689379586 |
| homeostatic | 9dpa | 381.1895978 | 443.2525339 | 412.2210658 | 0.213949407 |
| homeostatic | 9dpa | 155.5490037 | 87.65302967 | 121.6010167 | -0.825179828 |
| homeostatic | 9dpa | 295.689705 | 172.2871167 | 233.9884109 | -0.777855507 |
| homeostatic | 9dpa | 75.69345984 | 38.83506615 | 57.264263 | -0.970900977 |
| homeostatic | 9dpa | 1873.796336 | 1448.516834 | 1661.156585 | -0.371569363 |
| homeostatic | 9dpa | 0 | 41.71078151 | 20.85539075 | 7.771914184 |
| homeostatic | 9dpa | 0 | 41.6807653 | 20.84038265 | 7.770459018 |
| homeostatic | 9dpa | 104.7000918 | 70.85895095 | 87.77952137 | -0.560567364 |
| homeostatic | 9dpa | 2267.234381 | 2012.543441 | 2139.888911 | -0.172721422 |
| homeostatic | 9dpa | 52.17802473 | 27.86472132 | 40.02137302 | -0.919415587 |

| | | | | | |
|---|---|---|---|---|---|
| homeostatic | 9dpa | 1212.024476 | 756.4661609 | 984.2453183 | -0.678884313 |
| homeostatic | 9dpa | 1288.484146 | 872.2864387 | 1080.385292 | -0.563038365 |
| homeostatic | 9dpa | 364.6314659 | 209.2258058 | 286.9286358 | -0.798478907 |
| homeostatic | 9dpa | 20.6540284 | 45.90060023 | 33.27731431 | 1.143596569 |
| homeostatic | 9dpa | 262.6459599 | 357.2421838 | 309.9440719 | 0.445194401 |
| homeostatic | 9dpa | 37.59516054 | 0 | 18.79758027 | -7.763611885 |
| homeostatic | 9dpa | 0 | 41.42177903 | 20.71088952 | 7.762053348 |
| homeostatic | 9dpa | 429.4795175 | 336.5393078 | 383.0094126 | -0.348107795 |
| homeostatic | 9dpa | 37.57345756 | 0 | 18.78672878 | -7.762569056 |
| homeostatic | 9dpa | 37.56628066 | 0 | 18.78314033 | -7.76189682 |
| homeostatic | 9dpa | 0 | 41.37423886 | 20.68711943 | 7.760623146 |
| homeostatic | 9dpa | 34.71392752 | 105.447451 | 70.08068926 | 1.600395507 |
| homeostatic | 9dpa | 18.29454519 | 51.64836352 | 34.97145436 | 1.503405884 |
| homeostatic | 9dpa | 37.52703892 | 0 | 18.76351946 | -7.760363155 |
| homeostatic | 9dpa | 36.38698554 | 62.59837236 | 49.49267895 | 0.790577131 |
| homeostatic | 9dpa | 245.6537319 | 187.3959264 | 216.5248291 | -0.398220349 |
| homeostatic | 9dpa | 3.117974954 | 42.40460963 | 22.76129229 | 3.764376495 |
| homeostatic | 9dpa | 57.23015877 | 38.36843848 | 47.79929862 | -0.572440091 |
| homeostatic | 9dpa | 421.807167 | 774.1054583 | 597.9563127 | 0.875978714 |
| homeostatic | 9dpa | 141.7969044 | 14.37693974 | 78.08692207 | -3.29486434 |
| homeostatic | 9dpa | 0 | 41.21226978 | 20.60613489 | 7.75466037 |
| homeostatic | 9dpa | 916.9723377 | 170.3320029 | 543.6521703 | -2.429329871 |
| homeostatic | 9dpa | 111.8829044 | 78.4606798 | 95.1717921 | -0.517109405 |
| homeostatic | 9dpa | 225.9372862 | 112.5022769 | 169.2197815 | -1.008728863 |
| homeostatic | 9dpa | 494.9166272 | 443.7479342 | 469.3322807 | -0.158292719 |
| homeostatic | 9dpa | 134.350017 | 96.30604765 | 115.3280323 | -0.486530947 |
| homeostatic | 9dpa | 25843.44733 | 30528.69872 | 28186.07302 | 0.240455465 |
| homeostatic | 9dpa | 157.0705381 | 252.3531653 | 204.7118517 | 0.68300919 |
| homeostatic | 9dpa | 927.3532479 | 571.787517 | 749.5703825 | -0.696080003 |
| homeostatic | 9dpa | 37.94215478 | 65.63734065 | 51.78974772 | 0.784553124 |
| homeostatic | 9dpa | 37.25426238 | 0 | 18.62713119 | -7.750010497 |
| homeostatic | 9dpa | 119.2815739 | 259.5922713 | 189.4369226 | 1.119646138 |
| homeostatic | 9dpa | 37.22347691 | 0 | 18.61173845 | -7.748587481 |
| homeostatic | 9dpa | 61.83104914 | 24.82043898 | 43.32574406 | -1.333905926 |
| homeostatic | 9dpa | 14757.29652 | 17731.18837 | 16244.24244 | 0.264977802 |
| homeostatic | 9dpa | 3107.010288 | 3434.361279 | 3270.685783 | 0.144710335 |
| homeostatic | 9dpa | 208.288572 | 11.9290238 | 110.1087979 | -4.128217398 |
| homeostatic | 9dpa | 0 | 40.90667157 | 20.45333578 | 7.743926325 |
| homeostatic | 9dpa | 0 | 40.87529499 | 20.43764749 | 7.742972524 |
| homeostatic | 9dpa | 45.63481909 | 15.3794883 | 30.50715369 | -1.589510061 |
| homeostatic | 9dpa | 36.99653941 | 0 | 18.49826971 | -7.740126772 |
| homeostatic | 9dpa | 2984.863505 | 3334.613905 | 3159.738705 | 0.159604596 |
| homeostatic | 9dpa | 3113.692163 | 4185.098877 | 3649.39552 | 0.427108514 |
| homeostatic | 9dpa | 67024.62291 | 79735.97139 | 73380.29715 | 0.250541185 |
| homeostatic | 9dpa | 0 | 40.67603012 | 20.33801506 | 7.735875834 |

| | | | | | |
|---|---|---|---|---|---|
| homeostatic | 9dpa | 523.3356097 | 423.5293055 | 473.4324576 | -0.30453394 |
| homeostatic | 9dpa | 0 | 40.65313103 | 20.32656551 | 7.734754779 |
| homeostatic | 9dpa | 11.76151607 | 33.5979862 | 22.67975114 | 1.508757625 |
| homeostatic | 9dpa | 168.4454955 | 99.11322708 | 133.7793613 | -0.756394904 |
| homeostatic | 9dpa | 0 | 40.62710219 | 20.3135511 | 7.733933257 |
| homeostatic | 9dpa | 668.3066326 | 573.7659526 | 621.0362926 | -0.221188232 |
| homeostatic | 9dpa | 75.57534895 | 40.65545664 | 58.11540279 | -0.879146794 |
| homeostatic | 9dpa | 125.9082251 | 194.6563846 | 160.2823048 | 0.628668368 |
| homeostatic | 9dpa | 55.5690096 | 17.03283824 | 36.30092392 | -1.723592272 |
| homeostatic | 9dpa | 36.80630396 | 0 | 18.40315198 | -7.73293757 |
| homeostatic | 9dpa | 36.77104024 | 0 | 18.38552012 | -7.731304307 |
| homeostatic | 9dpa | 56.8375891 | 127.9899213 | 92.41375522 | 1.171892327 |
| homeostatic | 9dpa | 80.21250829 | 143.9574998 | 112.0850041 | 0.841634411 |
| homeostatic | 9dpa | 410.7885939 | 339.817898 | 375.3032459 | -0.272127091 |
| homeostatic | 9dpa | 323.5016573 | 245.8964459 | 284.6990516 | -0.398721239 |
| homeostatic | 9dpa | 0 | 40.40097065 | 20.20048532 | 7.726173232 |
| homeostatic | 9dpa | 36.6346436 | 0 | 18.3173218 | -7.726213061 |
| homeostatic | 9dpa | 53.13301808 | 97.25745134 | 75.19523471 | 0.874706918 |
| homeostatic | 9dpa | 1814.333057 | 1644.249964 | 1729.291511 | -0.141819875 |
| homeostatic | 9dpa | 61.88810427 | 43.99406324 | 52.94108376 | -0.49654427 |
| homeostatic | 9dpa | 39.14295418 | 5.588078812 | 22.3655165 | -2.794689562 |
| homeostatic | 9dpa | 0 | 40.3291094 | 20.1645547 | 7.723030539 |
| homeostatic | 9dpa | 0 | 40.27526135 | 20.13763067 | 7.721354811 |
| homeostatic | 9dpa | 22.17606427 | 42.93065597 | 32.55336012 | 0.945411021 |
| homeostatic | 9dpa | 113.7221377 | 68.6328161 | 91.17747692 | -0.7244242 |
| homeostatic | 9dpa | 106.0267991 | 135.5681541 | 120.7974766 | 0.348441466 |
| homeostatic | 9dpa | 170.4824714 | 203.5971878 | 187.0398296 | 0.257186183 |
| homeostatic | 9dpa | 367.5534574 | 312.9931125 | 340.273285 | -0.233615406 |
| homeostatic | 9dpa | 214.41722 | 162.7629259 | 188.5900729 | -0.403293258 |
| homeostatic | 9dpa | 1464.346219 | 998.9444792 | 1231.645349 | -0.552007312 |
| homeostatic | 9dpa | 7.279956316 | 50.62204787 | 28.95100209 | 2.787984753 |
| homeostatic | 9dpa | 6.875657145 | 37.32687527 | 22.10126621 | 2.450462744 |
| homeostatic | 9dpa | 41.0056707 | 26.82443924 | 33.91505497 | -0.62116953 |
| homeostatic | 9dpa | 0 | 40.09445893 | 20.04722946 | 7.715191888 |
| homeostatic | 9dpa | 0 | 40.09445893 | 20.04722946 | 7.715191888 |
| homeostatic | 9dpa | 0 | 40.09445893 | 20.04722946 | 7.715191888 |
| homeostatic | 9dpa | 1506.835658 | 957.3438273 | 1232.089743 | -0.654513956 |
| homeostatic | 9dpa | 131.0716575 | 170.1095707 | 150.5906141 | 0.365634124 |
| homeostatic | 9dpa | 61.7259676 | 43.945983 | 52.8359753 | -0.483846778 |
| homeostatic | 9dpa | 24.02144096 | 66.30314758 | 45.16229427 | 1.474575751 |
| homeostatic | 9dpa | 90.40323353 | 117.0025704 | 103.702902 | 0.372334409 |
| homeostatic | 9dpa | 148.6821658 | 26.22525788 | 87.45371185 | -2.504513034 |
| homeostatic | 9dpa | 54.92490394 | 38.30279067 | 46.6138473 | -0.502898687 |
| homeostatic | 9dpa | 112.8794679 | 280.7437296 | 196.8115987 | 1.313827654 |
| homeostatic | 9dpa | 394.8862823 | 455.1292039 | 425.0077431 | 0.21029244 |

| | | | | | |
|---|---|---|---|---|---|
| homeostatic | 9dpa | 31.51141805 | 18.27111659 | 24.89126732 | -0.793260643 |
| homeostatic | 9dpa | 240.8854685 | 325.3575479 | 283.1215082 | 0.437110169 |
| homeostatic | 9dpa | 370.8524406 | 168.8379868 | 269.8452137 | -1.131257897 |
| homeostatic | 9dpa | 149.1680358 | 199.6982048 | 174.4331203 | 0.418373834 |
| homeostatic | 9dpa | 1021.020671 | 795.4350699 | 908.2278707 | -0.361927689 |
| homeostatic | 9dpa | 24.3106574 | 59.12104065 | 41.71584903 | 1.287280901 |
| homeostatic | 9dpa | 37.69761331 | 69.44582752 | 53.57172041 | 0.887090458 |
| homeostatic | 9dpa | 171.8302121 | 118.6869045 | 145.2585583 | -0.539952173 |
| homeostatic | 9dpa | 41.34353611 | 83.14181559 | 62.24267585 | 1.010014691 |
| homeostatic | 9dpa | 36.06816861 | 0 | 18.0340843 | -7.703706394 |
| homeostatic | 9dpa | 70.18628798 | 31.76951295 | 50.97790047 | -1.139474776 |
| homeostatic | 9dpa | 36.19839834 | 54.53357075 | 45.36598455 | 0.600182308 |
| homeostatic | 9dpa | 678.9936085 | 605.6648741 | 642.3292413 | -0.162670748 |
| homeostatic | 9dpa | 1301.997016 | 1573.090393 | 1437.543704 | 0.273450577 |
| homeostatic | 9dpa | 27.87277712 | 10.82284426 | 19.34781069 | -1.355231203 |
| homeostatic | 9dpa | 1465.065187 | 1692.758248 | 1578.911717 | 0.208742515 |
| homeostatic | 9dpa | 35.91538088 | 0 | 17.95769044 | -7.697054162 |
| homeostatic | 9dpa | 471.7939096 | 354.5188052 | 413.1563574 | -0.413040969 |
| homeostatic | 9dpa | 51.71575142 | 88.21238429 | 69.96406786 | 0.76635298 |
| homeostatic | 9dpa | 55.82649336 | 20.81827558 | 38.32238447 | -1.409112288 |
| homeostatic | 9dpa | 35.86271033 | 0 | 17.93135516 | -7.694975202 |
| homeostatic | 9dpa | 99.60553029 | 71.60006989 | 85.60280009 | -0.477805809 |
| homeostatic | 9dpa | 93.87360316 | 65.09227117 | 79.48293716 | -0.526327365 |
| homeostatic | 9dpa | 35.85087532 | 0 | 17.92543766 | -7.69437122 |
| homeostatic | 9dpa | 225.5658087 | 276.3200707 | 250.9429397 | 0.296789478 |
| homeostatic | 9dpa | 39.8800568 | 8.48587482 | 24.18296581 | -2.233743703 |
| homeostatic | 9dpa | 516.1677053 | 436.9062124 | 476.5369589 | -0.2409455 |
| homeostatic | 9dpa | 87.01638382 | 57.05790727 | 72.03714554 | -0.600866626 |
| homeostatic | 9dpa | 0 | 39.43148359 | 19.71574179 | 7.691960336 |
| homeostatic | 9dpa | 7264.958894 | 7878.518595 | 7571.738745 | 0.117236454 |
| homeostatic | 9dpa | 1962.887856 | 1463.458631 | 1713.173244 | -0.42435052 |
| homeostatic | 9dpa | 31.60427231 | 48.52231387 | 40.06329309 | 0.614094124 |
| homeostatic | 9dpa | 82.62629099 | 156.540919 | 119.583605 | 0.918268777 |
| homeostatic | 9dpa | 77.46093517 | 154.7303492 | 116.0956422 | 0.994463641 |
| homeostatic | 9dpa | 70.07206337 | 40.0864387 | 55.07925103 | -0.817527692 |
| homeostatic | 9dpa | 0 | 39.27173021 | 19.6358651 | 7.685883807 |
| homeostatic | 9dpa | 209.8826378 | 251.5496463 | 230.716142 | 0.260810192 |
| homeostatic | 9dpa | 0 | 39.25878864 | 19.62939432 | 7.68523546 |
| homeostatic | 9dpa | 0 | 39.27901026 | 19.63950513 | 7.685218281 |
| homeostatic | 9dpa | 1029.114946 | 1223.511679 | 1126.313313 | 0.250217783 |
| homeostatic | 9dpa | 1865.994626 | 1159.074735 | 1512.53468 | -0.686343098 |
| homeostatic | 9dpa | 33.48003678 | 52.17710134 | 42.82856906 | 0.624906606 |
| homeostatic | 9dpa | 102.8926903 | 52.5065924 | 77.69964136 | -0.973200929 |
| homeostatic | 9dpa | 3226.437433 | 2614.197368 | 2920.3174 | -0.302989468 |
| homeostatic | 9dpa | 35.55683281 | 0 | 17.7784164 | -7.682489521 |

| | | | | | |
|---|---|---|---|---|---|
| homeostatic | 9dpa | 35.53484836 | 0 | 17.76742418 | -7.681599869 |
| homeostatic | 9dpa | 6527.873912 | 4057.033696 | 5292.453804 | -0.686305358 |
| homeostatic | 9dpa | 126.9362179 | 151.5406756 | 139.2384468 | 0.263349188 |
| homeostatic | 9dpa | 35.48855693 | 0 | 17.74427846 | -7.679953306 |
| homeostatic | 9dpa | 6.495781155 | 86.9571394 | 46.72646028 | 3.74267603 |
| homeostatic | 9dpa | 255.3737328 | 353.3362685 | 304.3550007 | 0.465934396 |
| homeostatic | 9dpa | 55.2257753 | 38.59770337 | 46.91173934 | -0.511024689 |
| homeostatic | 9dpa | 0 | 38.98307988 | 19.49153994 | 7.674748084 |
| homeostatic | 9dpa | 30.39726845 | 9.084220624 | 19.74074454 | -1.729195113 |
| homeostatic | 9dpa | 119.495235 | 150.8286662 | 135.1619506 | 0.340595124 |
| homeostatic | 9dpa | 734.9276438 | 840.5305782 | 787.729111 | 0.195025931 |
| homeostatic | 9dpa | 0 | 38.91693457 | 19.45846728 | 7.672093277 |
| homeostatic | 9dpa | 1858.730787 | 2197.960039 | 2028.345413 | 0.242160802 |
| homeostatic | 9dpa | 35.29180978 | 0 | 17.64590489 | -7.671692467 |
| homeostatic | 9dpa | 177.4678552 | 118.0176373 | 147.7427462 | -0.582588908 |
| homeostatic | 9dpa | 3505.791323 | 4321.2858 | 3913.538561 | 0.301878573 |
| homeostatic | 9dpa | 34.79628552 | 13.51440749 | 24.15534651 | -1.376832175 |
| homeostatic | 9dpa | 502.1815933 | 414.613852 | 458.3977226 | -0.277784257 |
| homeostatic | 9dpa | 46.14016049 | 94.73201939 | 70.43608994 | 1.034541398 |
| homeostatic | 9dpa | 223.2159407 | 46.48089776 | 134.8484192 | -2.261709685 |
| homeostatic | 9dpa | 146.72751 | 120.7714288 | 133.7494694 | -0.282292522 |
| homeostatic | 9dpa | 34.60616346 | 22.76110904 | 28.68363625 | -0.613629372 |
| homeostatic | 9dpa | 357.2165258 | 267.2806986 | 312.2486122 | -0.418329199 |
| homeostatic | 9dpa | 71.14871792 | 29.4696886 | 50.30920326 | -1.271509 |
| homeostatic | 9dpa | 1770.431787 | 2260.439398 | 2015.435592 | 0.352778256 |
| homeostatic | 9dpa | 88.21103104 | 33.20918521 | 60.71010812 | -1.409658328 |
| homeostatic | 9dpa | 61.16765298 | 23.37499804 | 42.27132551 | -1.380054303 |
| homeostatic | 9dpa | 78.62332558 | 36.23561861 | 57.4294721 | -1.114770915 |
| homeostatic | 9dpa | 1026.437709 | 1263.371877 | 1144.904793 | 0.298796485 |
| homeostatic | 9dpa | 416.3466881 | 501.0961725 | 458.7214303 | 0.262397183 |
| homeostatic | 9dpa | 1762.899191 | 1426.104427 | 1594.501809 | -0.306152722 |
| homeostatic | 9dpa | 24.91242309 | 88.30016497 | 56.60629403 | 1.830019521 |
| homeostatic | 9dpa | 93.58361237 | 138.4824178 | 116.0330151 | 0.561642986 |
| homeostatic | 9dpa | 214.4342228 | 92.80453138 | 153.6193771 | -1.208232929 |
| homeostatic | 9dpa | 298.0332024 | 188.4482893 | 243.2407458 | -0.663648472 |
| homeostatic | 9dpa | 0 | 38.56374176 | 19.28187088 | 7.659019016 |
| homeostatic | 9dpa | 34.9494641 | 0 | 17.47473205 | -7.658164658 |
| homeostatic | 9dpa | 111.4719602 | 74.54555587 | 93.00875805 | -0.581355519 |
| homeostatic | 9dpa | 50.2760225 | 68.1964847 | 59.2362536 | 0.431997987 |
| homeostatic | 9dpa | 68.36630022 | 2.17056569 | 35.26843295 | -4.937108195 |
| homeostatic | 9dpa | 544.9992205 | 669.6043876 | 607.3018041 | 0.295289966 |
| homeostatic | 9dpa | 45.78763301 | 71.74525991 | 58.76644646 | 0.6425701 |
| homeostatic | 9dpa | 34.86966369 | 0 | 17.43483185 | -7.655036443 |
| homeostatic | 9dpa | 51.75523807 | 22.77871056 | 37.26697431 | -1.174776351 |
| homeostatic | 9dpa | 141.8470831 | 56.61518963 | 99.23113638 | -1.328668442 |

| | | | | | |
|---|---|---|---|---|---|
| homeostatic | 9dpa | 518.5942364 | 633.2926743 | 575.9434554 | 0.291605923 |
| homeostatic | 9dpa | 36.02793999 | 120.8404254 | 78.4341827 | 1.748568043 |
| homeostatic | 9dpa | 891.5254292 | 1322.325281 | 1106.925355 | 0.568721358 |
| homeostatic | 9dpa | 32.81926257 | 64.53368902 | 48.67647579 | 0.980799899 |
| homeostatic | 9dpa | 524.1320139 | 585.6919778 | 554.9119958 | 0.163628024 |
| homeostatic | 9dpa | 8.439836409 | 62.62140659 | 35.5306215 | 2.897254498 |
| homeostatic | 9dpa | 660.6206046 | 481.2622045 | 570.9414046 | -0.458411166 |
| homeostatic | 9dpa | 64.2976199 | 33.44061309 | 48.86911649 | -0.957650173 |
| homeostatic | 9dpa | 0 | 38.21921744 | 19.10960872 | 7.645494979 |
| homeostatic | 9dpa | 0 | 38.17865523 | 19.08932761 | 7.645050568 |
| homeostatic | 9dpa | 34.59184132 | 0 | 17.29592066 | -7.64319416 |
| homeostatic | 9dpa | 438.092514 | 168.2732791 | 303.1828966 | -1.383434816 |
| homeostatic | 9dpa | 2412.15014 | 1800.178386 | 2106.164263 | -0.422628534 |
| homeostatic | 9dpa | 4246.968828 | 4829.876948 | 4538.422888 | 0.185397035 |
| homeostatic | 9dpa | 311.317749 | 355.4376276 | 333.3776883 | 0.196251341 |
| homeostatic | 9dpa | 1586.378324 | 2352.002485 | 1969.190405 | 0.568282507 |
| homeostatic | 9dpa | 520.1642429 | 405.0556155 | 462.6099292 | -0.362384497 |
| homeostatic | 9dpa | 3.328011923 | 44.68265076 | 24.00533134 | 3.757136513 |
| homeostatic | 9dpa | 83.24737851 | 124.2172707 | 103.7323246 | 0.580071622 |
| homeostatic | 9dpa | 148.9850405 | 91.91974249 | 120.4523915 | -0.698223156 |
| homeostatic | 9dpa | 31.0080547 | 84.39448952 | 57.70127211 | 1.438482852 |
| homeostatic | 9dpa | 57.98018106 | 170.7152732 | 114.3477271 | 1.554850476 |
| homeostatic | 9dpa | 1660.986398 | 2140.739498 | 1900.862948 | 0.367167521 |
| homeostatic | 9dpa | 40.88964513 | 13.20375031 | 27.04669772 | -1.635730232 |
| homeostatic | 9dpa | 183.6181992 | 133.1686516 | 158.3934254 | -0.461206022 |
| homeostatic | 9dpa | 55.47965949 | 29.73707487 | 42.60836718 | -0.903997092 |
| homeostatic | 9dpa | 59.25740277 | 81.4128259 | 70.33511434 | 0.467237073 |
| homeostatic | 9dpa | 275.9783035 | 231.781725 | 253.8800142 | -0.259564858 |
| homeostatic | 9dpa | 229.2354073 | 149.3693021 | 189.3023547 | -0.612758719 |
| homeostatic | 9dpa | 26.03284237 | 12.46801401 | 19.25042819 | -1.0935282 |
| homeostatic | 9dpa | 26.11369371 | 46.79165826 | 36.45267598 | 0.836554344 |
| homeostatic | 9dpa | 240.435279 | 198.5247869 | 219.480033 | -0.276643142 |
| homeostatic | 9dpa | 82.5837322 | 153.1167327 | 117.8502325 | 0.895369579 |
| homeostatic | 9dpa | 82.22964029 | 54.61415238 | 68.42189634 | -0.589051143 |
| homeostatic | 9dpa | 274.671815 | 98.68806324 | 186.6799391 | -1.476783241 |
| homeostatic | 9dpa | 380.6793293 | 262.0011602 | 321.3402447 | -0.540260504 |
| homeostatic | 9dpa | 686.7421799 | 339.0435219 | 512.8928509 | -1.017548126 |
| homeostatic | 9dpa | 123.0013505 | 267.4395075 | 195.220429 | 1.119548424 |
| homeostatic | 9dpa | 38.60983074 | 19.62111745 | 29.1154741 | -0.973275155 |
| homeostatic | 9dpa | 34.19862865 | 0 | 17.09931432 | -7.626863181 |
| homeostatic | 9dpa | 0 | 37.70285166 | 18.85142583 | 7.625729209 |
| homeostatic | 9dpa | 34.17927057 | 0 | 17.08963529 | -7.625718238 |
| homeostatic | 9dpa | 412.3483926 | 286.8614233 | 349.604908 | -0.526496902 |
| homeostatic | 9dpa | 0 | 37.58060178 | 18.79030089 | 7.622423444 |
| homeostatic | 9dpa | 207.1451213 | 169.60833 | 188.3767256 | -0.280193551 |

| | | | | | |
|---|---|---|---|---|---|
| homeostatic | 9dpa | 111.9895556 | 85.84420948 | 98.91688253 | -0.381645551 |
| homeostatic | 9dpa | 0 | 37.5054171 | 18.75270855 | 7.619574849 |
| homeostatic | 9dpa | 24.48353 | 68.50141398 | 46.49247199 | 1.488253856 |
| homeostatic | 9dpa | 119.3970334 | 36.56259577 | 77.97981458 | -1.712157217 |
| homeostatic | 9dpa | 1262.293831 | 1553.538099 | 1407.915965 | 0.29937803 |
| homeostatic | 9dpa | 89.02668284 | 63.84482115 | 76.435752 | -0.493343664 |
| homeostatic | 9dpa | 237.0387749 | 172.9366006 | 204.9876877 | -0.458518342 |
| homeostatic | 9dpa | 132.9149399 | 86.27312951 | 109.5940347 | -0.624894352 |
| homeostatic | 9dpa | 33.96844805 | 0 | 16.98422403 | -7.617062008 |
| homeostatic | 9dpa | 33.91308186 | 20.82098006 | 27.36703096 | -0.728935091 |
| homeostatic | 9dpa | 86.41771129 | 142.6608798 | 114.5392955 | 0.726772119 |
| homeostatic | 9dpa | 503.9709794 | 607.1017045 | 555.536342 | 0.268980756 |
| homeostatic | 9dpa | 33.9153438 | 0 | 16.9576719 | -7.614693357 |
| homeostatic | 9dpa | 33.9153438 | 0 | 16.9576719 | -7.614693357 |
| homeostatic | 9dpa | 508.4760466 | 413.9333436 | 461.2046951 | -0.297074061 |
| homeostatic | 9dpa | 33.89683193 | 0 | 16.94841597 | -7.613643638 |
| homeostatic | 9dpa | 14.22813981 | 65.53989028 | 39.88401505 | 2.204406093 |
| homeostatic | 9dpa | 0 | 37.27712911 | 18.63856455 | 7.6100719 |
| homeostatic | 9dpa | 37.29674717 | 14.27255464 | 25.7846509 | -1.365764497 |
| homeostatic | 9dpa | 7320.945464 | 8024.79521 | 7672.870337 | 0.132001125 |
| homeostatic | 9dpa | 33.80615054 | 0 | 16.90307527 | -7.610291125 |
| homeostatic | 9dpa | 293.9093042 | 340.2184208 | 317.0638625 | 0.216600219 |
| homeostatic | 9dpa | 245.8327423 | 305.2817779 | 275.5572601 | 0.311969103 |
| homeostatic | 9dpa | 415.6406884 | 352.4851182 | 384.0629033 | -0.23631719 |
| homeostatic | 9dpa | 819.4250486 | 564.7565885 | 692.0908186 | -0.539185448 |
| homeostatic | 9dpa | 42.78160607 | 16.69097127 | 29.73628867 | -1.339850321 |
| homeostatic | 9dpa | 79.99899473 | 40.52379693 | 60.26139583 | -0.986979595 |
| homeostatic | 9dpa | 940.3536129 | 1098.673431 | 1019.513522 | 0.226273862 |
| homeostatic | 9dpa | 119.0592762 | 38.84499541 | 78.95213582 | -1.617980885 |
| homeostatic | 9dpa | 0 | 37.0141237 | 18.50706185 | 7.599506746 |
| homeostatic | 9dpa | 33.58647304 | 0 | 16.79323652 | -7.600230966 |
| homeostatic | 9dpa | 1005.564027 | 896.0575954 | 950.8108113 | -0.169026174 |
| homeostatic | 9dpa | 2752.519516 | 2222.118422 | 2487.318969 | -0.308528943 |
| homeostatic | 9dpa | 1413.928354 | 1137.257094 | 1275.592724 | -0.313976842 |
| homeostatic | 9dpa | 999.97872 | 752.3399907 | 876.1593553 | -0.409054129 |
| homeostatic | 9dpa | 66.02329219 | 42.76944829 | 54.39637024 | -0.625330893 |
| homeostatic | 9dpa | 33.5108003 | 0 | 16.75540015 | -7.597170777 |
| homeostatic | 9dpa | 3746.908189 | 3274.878942 | 3510.893566 | -0.195105257 |
| homeostatic | 9dpa | 197.6470901 | 106.0523406 | 151.8497153 | -0.894557578 |
| homeostatic | 9dpa | 6913.429389 | 5367.42598 | 6140.427685 | -0.364958898 |
| homeostatic | 9dpa | 65.68152736 | 97.2350402 | 81.45828378 | 0.565366595 |
| homeostatic | 9dpa | 180.9521551 | 216.9049761 | 198.9285656 | 0.257216588 |
| homeostatic | 9dpa | 30.42849841 | 50.00618356 | 40.21734099 | 0.722720458 |
| homeostatic | 9dpa | 2771.235946 | 3053.769007 | 2912.502476 | 0.141004554 |
| homeostatic | 9dpa | 65.68413111 | 23.51919012 | 44.60166061 | -1.495336886 |

| | | | | | |
|---|---|---|---|---|---|
| homeostatic | 9dpa | 557.512705 | 481.3313774 | 519.4220412 | -0.212460183 |
| homeostatic | 9dpa | 73.60066582 | 53.88128112 | 63.74097347 | -0.438656374 |
| homeostatic | 9dpa | 52.48950533 | 30.48402203 | 41.48676368 | -0.765437312 |
| homeostatic | 9dpa | 147.9519753 | 269.5846017 | 208.7682885 | 0.867514688 |
| homeostatic | 9dpa | 0 | 36.7588875 | 18.37944375 | 7.590008532 |
| homeostatic | 9dpa | 735.563791 | 545.1131616 | 640.3384763 | -0.430269657 |
| homeostatic | 9dpa | 0 | 36.70607036 | 18.35303518 | 7.588680973 |
| homeostatic | 9dpa | 473.5457962 | 837.8654439 | 655.70562 | 0.824134496 |
| homeostatic | 9dpa | 63.33546983 | 32.62995263 | 47.98271123 | -0.962290675 |
| homeostatic | 9dpa | 33.30677585 | 0 | 16.65338793 | -7.588647201 |
| homeostatic | 9dpa | 6051.38828 | 4139.79726 | 5095.59277 | -0.547742053 |
| homeostatic | 9dpa | 33.26229988 | 0 | 16.63114994 | -7.586816497 |
| homeostatic | 9dpa | 33.23264923 | 0 | 16.61632461 | -7.58559488 |
| homeostatic | 9dpa | 39.43134706 | 25.12217744 | 32.27676225 | -0.638297047 |
| homeostatic | 9dpa | 512.8360303 | 446.6884404 | 479.7622354 | -0.200189636 |
| homeostatic | 9dpa | 976.5355572 | 1083.493305 | 1030.014431 | 0.152215073 |
| homeostatic | 9dpa | 7.654271506 | 53.58896769 | 30.6216196 | 2.811711688 |
| homeostatic | 9dpa | 174.0348109 | 117.9676426 | 146.0012268 | -0.560922831 |
| homeostatic | 9dpa | 0 | 36.47014171 | 18.23507085 | 7.577987879 |
| homeostatic | 9dpa | 170.830537 | 202.2337435 | 186.5321402 | 0.24148696 |
| homeostatic | 9dpa | 16.61483888 | 39.40884546 | 28.01184217 | 1.253863719 |
| homeostatic | 9dpa | 33.04004164 | 0 | 16.52002082 | -7.577120615 |
| homeostatic | 9dpa | 376.6989506 | 223.4289863 | 300.0639684 | -0.750338544 |
| homeostatic | 9dpa | 4427.092849 | 3097.5902 | 3762.341524 | -0.515110001 |
| homeostatic | 9dpa | 32.96683637 | 0 | 16.48341819 | -7.573765127 |
| homeostatic | 9dpa | 126.8857123 | 159.7412106 | 143.3134614 | 0.34109433 |
| homeostatic | 9dpa | 35.53238748 | 13.40152364 | 24.46695556 | -1.399321305 |
| homeostatic | 9dpa | 485.7403404 | 365.3292173 | 425.5347788 | -0.408983431 |
| homeostatic | 9dpa | 9392.069669 | 10346.89939 | 9869.484528 | 0.140142913 |
| homeostatic | 9dpa | 808.0360107 | 672.912416 | 740.4742133 | -0.264547075 |
| homeostatic | 9dpa | 0 | 36.17326582 | 18.08663291 | 7.56710945 |
| homeostatic | 9dpa | 994.9890955 | 1122.474011 | 1058.731553 | 0.173604499 |
| homeostatic | 9dpa | 55.75314691 | 73.84104659 | 64.79709675 | 0.409777307 |
| homeostatic | 9dpa | 57.47207636 | 34.12359179 | 45.79783407 | -0.769846932 |
| homeostatic | 9dpa | 66.44027361 | 108.2108023 | 87.32553796 | 0.710518578 |
| homeostatic | 9dpa | 279.5037783 | 9.8510289 | 144.6774036 | -4.816864265 |
| homeostatic | 9dpa | 216.8533438 | 319.4559312 | 268.1546375 | 0.55897996 |
| homeostatic | 9dpa | 125.8921041 | 158.7118625 | 142.3019833 | 0.330967898 |
| homeostatic | 9dpa | 43.18682948 | 25.17513845 | 34.18098396 | -0.774726257 |
| homeostatic | 9dpa | 68.27366163 | 41.49945221 | 54.88655692 | -0.70799273 |
| homeostatic | 9dpa | 815.354499 | 941.3666642 | 878.3605816 | 0.210977878 |
| homeostatic | 9dpa | 34.82258238 | 14.11640341 | 24.4694929 | -1.309412237 |
| homeostatic | 9dpa | 43.89127712 | 78.26131578 | 61.07629645 | 0.841889445 |
| homeostatic | 9dpa | 100.0288416 | 71.0465053 | 85.53767343 | -0.483297129 |
| homeostatic | 9dpa | 0 | 35.99419934 | 17.99709967 | 7.559446909 |

| | | | | | |
|---|---|---|---|---|---|
| homeostatic | 9dpa | 96.20313258 | 51.33307664 | 73.76810461 | -0.90897499 |
| homeostatic | 9dpa | 149.091254 | 197.1597133 | 173.1254836 | 0.404761358 |
| homeostatic | 9dpa | 0 | 35.98678673 | 17.99339337 | 7.558950385 |
| homeostatic | 9dpa | 37.98494689 | 19.06627385 | 28.52561037 | -0.995913134 |
| homeostatic | 9dpa | 0 | 35.94149664 | 17.97074832 | 7.557338465 |
| homeostatic | 9dpa | 608.149369 | 701.3849507 | 654.7671598 | 0.203030001 |
| homeostatic | 9dpa | 0 | 35.92830205 | 17.96415102 | 7.556385302 |
| homeostatic | 9dpa | 1437.638228 | 1694.124227 | 1565.881227 | 0.23617903 |
| homeostatic | 9dpa | 3.833485973 | 48.61472723 | 26.2241066 | 3.644413985 |
| homeostatic | 9dpa | 0 | 35.8892588 | 17.9446294 | 7.555014383 |
| homeostatic | 9dpa | 1766.067131 | 2189.628289 | 1977.84771 | 0.311379804 |
| homeostatic | 9dpa | 91.48637377 | 40.77114811 | 66.12876094 | -1.166481141 |
| homeostatic | 9dpa | 0 | 35.81868291 | 17.90934146 | 7.553200272 |
| homeostatic | 9dpa | 1162.249508 | 1386.355161 | 1274.302335 | 0.25562879 |
| homeostatic | 9dpa | 32.5105136 | 0 | 16.2552568 | -7.553652929 |
| homeostatic | 9dpa | 1431.599964 | 1223.436086 | 1327.518025 | -0.226603611 |
| homeostatic | 9dpa | 32.48976563 | 0 | 16.24488282 | -7.552482012 |
| homeostatic | 9dpa | 32.48329138 | 0 | 16.24164569 | -7.552038099 |
| homeostatic | 9dpa | 32.48329138 | 0 | 16.24164569 | -7.552038099 |
| homeostatic | 9dpa | 451.8174339 | 773.3085206 | 612.5629773 | 0.775375098 |
| homeostatic | 9dpa | 121.7285421 | 52.16766631 | 86.94810421 | -1.217459395 |
| homeostatic | 9dpa | 87.70143504 | 110.7397663 | 99.22060065 | 0.336032539 |
| homeostatic | 9dpa | 34.39264619 | 18.70737656 | 26.55001137 | -0.859941264 |
| homeostatic | 9dpa | 23.5171967 | 85.34888416 | 54.43304043 | 1.865167946 |
| homeostatic | 9dpa | 68.21266609 | 103.9691334 | 86.09089975 | 0.604193253 |
| homeostatic | 9dpa | 188.7982444 | 246.6016248 | 217.6999346 | 0.38219888 |
| homeostatic | 9dpa | 32.38203219 | 0 | 16.19101609 | -7.547745354 |
| homeostatic | 9dpa | 0 | 35.65818058 | 17.82909029 | 7.546452893 |
| homeostatic | 9dpa | 44.19895285 | 65.25370361 | 54.72632823 | 0.561222177 |
| homeostatic | 9dpa | 118.3237 | 28.59910854 | 73.46140425 | -2.051730195 |
| homeostatic | 9dpa | 30784.89038 | 60448.13643 | 45616.5134 | 0.973466284 |
| homeostatic | 9dpa | 681.1217835 | 584.2309 | 632.6763418 | -0.219526691 |
| homeostatic | 9dpa | 32.30107954 | 0 | 16.15053977 | -7.544065912 |
| homeostatic | 9dpa | 32.30107954 | 0 | 16.15053977 | -7.544065912 |
| homeostatic | 9dpa | 595.7413939 | 696.5267033 | 646.1340486 | 0.226852387 |
| homeostatic | 9dpa | 82.79674829 | 53.37283289 | 68.08479059 | -0.649823189 |
| homeostatic | 9dpa | 1505.450738 | 1209.98981 | 1357.720274 | -0.316181903 |
| homeostatic | 9dpa | 491.8077989 | 552.1968996 | 522.0023492 | 0.167659131 |
| homeostatic | 9dpa | 333.7633206 | 44.91543898 | 189.3393798 | -2.89395091 |
| homeostatic | 9dpa | 32.2851586 | 0 | 16.1425793 | -7.543317926 |
| homeostatic | 9dpa | 195.8953967 | 127.2823127 | 161.5888547 | -0.62621893 |
| homeostatic | 9dpa | 394.928638 | 472.3706275 | 433.6496327 | 0.26102452 |
| homeostatic | 9dpa | 110.1976115 | 87.86151387 | 99.02956268 | -0.331780128 |
| homeostatic | 9dpa | 2054.857053 | 2448.166733 | 2251.511893 | 0.251684954 |
| homeostatic | 9dpa | 145.4218271 | 177.322213 | 161.3720201 | 0.279577883 |

| | | | | | |
|---|---|---|---|---|---|
| homeostatic | 9dpa | 0 | 18.40737488 | 9.203687438 | 6.592106752 |
| homeostatic | 9dpa | 32.20331892 | 0 | 16.10165946 | -7.539547624 |
| homeostatic | 9dpa | 32.19326161 | 0 | 16.0966308 | -7.539298032 |
| homeostatic | 9dpa | 3667.887771 | 4656.903323 | 4162.395547 | 0.344783244 |
| homeostatic | 9dpa | 32.160545 | 0 | 16.0802725 | -7.537914061 |
| homeostatic | 9dpa | 184.354698 | 221.0863253 | 202.7205116 | 0.261722617 |
| homeostatic | 9dpa | 0 | 35.40561546 | 17.70280773 | 7.535952482 |
| homeostatic | 9dpa | 716.3111213 | 845.9668038 | 781.1389625 | 0.240974115 |
| homeostatic | 9dpa | 0 | 35.37747501 | 17.6887375 | 7.534090689 |
| homeostatic | 9dpa | 59.02988373 | 33.56548664 | 46.29768519 | -0.820676333 |
| homeostatic | 9dpa | 0 | 35.28363355 | 17.64181678 | 7.530731157 |
| homeostatic | 9dpa | 262.7465114 | 342.5130005 | 302.6297559 | 0.386490245 |
| homeostatic | 9dpa | 165.9644619 | 204.4653121 | 185.214887 | 0.305751293 |
| homeostatic | 9dpa | 59.3148265 | 32.88466075 | 46.09974363 | -0.855485131 |
| homeostatic | 9dpa | 102.4733066 | 139.0837999 | 120.7785533 | 0.432683543 |
| homeostatic | 9dpa | 1764.087725 | 2162.263515 | 1963.17562 | 0.29327954 |
| homeostatic | 9dpa | 31.93509698 | 0 | 15.96754849 | -7.527639824 |
| homeostatic | 9dpa | 161.9593527 | 196.6443521 | 179.3018524 | 0.27478148 |
| homeostatic | 9dpa | 60.21047452 | 24.67847509 | 42.44447481 | -1.266772157 |
| homeostatic | 9dpa | 0 | 35.1390768 | 17.5695384 | 7.524220381 |
| homeostatic | 9dpa | 0 | 35.1390768 | 17.5695384 | 7.524220381 |
| homeostatic | 9dpa | 166.1186052 | 98.04471695 | 132.0816611 | -0.761328029 |
| homeostatic | 9dpa | 548.128955 | 679.8708743 | 613.9999146 | 0.31343428 |
| homeostatic | 9dpa | 2022.353015 | 1637.214821 | 1829.783918 | -0.305054311 |
| homeostatic | 9dpa | 0 | 35.06784977 | 17.53392488 | 7.521475497 |
| homeostatic | 9dpa | 1311.813256 | 1196.396082 | 1254.104669 | -0.132253337 |
| homeostatic | 9dpa | 170.186016 | 293.2407928 | 231.7134044 | 0.784256306 |
| homeostatic | 9dpa | 75.16885241 | 50.8794651 | 63.02415876 | -0.570144526 |
| homeostatic | 9dpa | 37.90141539 | 67.14063778 | 52.52102658 | 0.818994819 |
| homeostatic | 9dpa | 82.60913349 | 50.46500912 | 66.53707131 | -0.704777308 |
| homeostatic | 9dpa | 0 | 34.97892495 | 17.48946247 | 7.518391931 |
| homeostatic | 9dpa | 235.8992904 | 301.5094427 | 268.7043665 | 0.349615875 |
| homeostatic | 9dpa | 59.18391255 | 41.52750541 | 50.35570898 | -0.531880756 |
| homeostatic | 9dpa | 0 | 34.91143395 | 17.45571697 | 7.51564124 |
| homeostatic | 9dpa | 271.2751 | 219.6456388 | 245.4603694 | -0.300846646 |
| homeostatic | 9dpa | 8249.28625 | 8571.500032 | 8410.393141 | 0.055964126 |
| homeostatic | 9dpa | 516.8277835 | 427.411369 | 472.1195763 | -0.277655625 |
| homeostatic | 9dpa | 583.4517737 | 693.6685127 | 638.5601432 | 0.249849562 |
| homeostatic | 9dpa | 529.8342003 | 389.0161945 | 459.4251974 | -0.448039826 |
| homeostatic | 9dpa | 17.35554302 | 87.13648977 | 52.2460164 | 2.3316505 |
| homeostatic | 9dpa | 28.21051408 | 68.37859828 | 48.29455618 | 1.285383634 |
| homeostatic | 9dpa | 4.284484322 | 53.45012485 | 28.86730459 | 3.624236015 |
| homeostatic | 9dpa | 352.3933634 | 12.43664184 | 182.4150026 | -4.825852304 |
| homeostatic | 9dpa | 207.5409808 | 83.95029963 | 145.7456402 | -1.31103321 |
| homeostatic | 9dpa | 176.9410967 | 110.1585471 | 143.5498219 | -0.680879424 |

| | | | | | |
|---|---|---|---|---|---|
| homeostatic | 9dpa | 62.68886875 | 120.7016333 | 91.69525102 | 0.946452143 |
| homeostatic | 9dpa | 124.1848958 | 174.6934081 | 149.439152 | 0.496416618 |
| homeostatic | 9dpa | 82.92759242 | 63.5729871 | 73.25028976 | -0.385623769 |
| homeostatic | 9dpa | 76.73620732 | 33.39824591 | 55.06722662 | -1.186994378 |
| homeostatic | 9dpa | 31.53852318 | 0 | 15.76926159 | -7.509823856 |
| homeostatic | 9dpa | 2140.268036 | 1645.242985 | 1892.75551 | -0.379495498 |
| homeostatic | 9dpa | 6797.006662 | 9700.884254 | 8248.945458 | 0.513318167 |
| homeostatic | 9dpa | 37.51833508 | 122.584898 | 80.05161654 | 1.705844862 |
| homeostatic | 9dpa | 31.12440442 | 166.4585811 | 98.79149274 | 2.415303576 |
| homeostatic | 9dpa | 31.51012769 | 0 | 15.75506384 | -7.508781983 |
| homeostatic | 9dpa | 489.8558454 | 345.8430823 | 417.8494638 | -0.501473724 |
| homeostatic | 9dpa | 0 | 34.69694459 | 17.34847229 | 7.507155043 |
| homeostatic | 9dpa | 244.6803244 | 349.7783914 | 297.2293579 | 0.516287831 |
| homeostatic | 9dpa | 117.8693093 | 256.5886491 | 187.2289792 | 1.119695526 |
| homeostatic | 9dpa | 324.9681593 | 222.8019877 | 273.8850735 | -0.544442216 |
| homeostatic | 9dpa | 41.65574814 | 27.34007367 | 34.4979109 | -0.587536427 |
| homeostatic | 9dpa | 240.3885759 | 293.9615106 | 267.1750432 | 0.293130578 |
| homeostatic | 9dpa | 610.1871566 | 536.1155569 | 573.1513567 | -0.187846553 |
| homeostatic | 9dpa | 183.4108496 | 144.8291343 | 164.119992 | -0.349671096 |
| homeostatic | 9dpa | 425.0055697 | 367.2001243 | 396.102847 | -0.20746767 |
| homeostatic | 9dpa | 35.14998739 | 183.0335808 | 109.0917841 | 2.381894933 |
| homeostatic | 9dpa | 1710.299106 | 2081.836974 | 1896.06804 | 0.284684819 |
| homeostatic | 9dpa | 31.41543449 | 0 | 15.70771724 | -7.503965616 |
| homeostatic | 9dpa | 31.38417986 | 0 | 15.69208993 | -7.503145762 |
| homeostatic | 9dpa | 2.858143708 | 34.32733185 | 18.59273778 | 3.585913588 |
| homeostatic | 9dpa | 31.36603967 | 0 | 15.68301983 | -7.501534142 |
| homeostatic | 9dpa | 0 | 34.53902453 | 17.26951226 | 7.499476475 |
| homeostatic | 9dpa | 333.2235012 | 137.231444 | 235.2274726 | -1.279362651 |
| homeostatic | 9dpa | 37.81322589 | 23.76108156 | 30.78715373 | -0.664018816 |
| homeostatic | 9dpa | 163.3492904 | 111.6013049 | 137.4752977 | -0.548337277 |
| homeostatic | 9dpa | 31.26646995 | 0 | 15.63323497 | -7.497549043 |
| homeostatic | 9dpa | 143.7925745 | 82.99953175 | 113.3960531 | -0.790737362 |
| homeostatic | 9dpa | 294.6978164 | 193.4349293 | 244.0663729 | -0.609292242 |
| homeostatic | 9dpa | 224.8758594 | 192.7437297 | 208.8097945 | -0.223664776 |
| homeostatic | 9dpa | 55.86965989 | 75.54548609 | 65.70757299 | 0.43375684 |
| homeostatic | 9dpa | 252.6782615 | 393.1008444 | 322.8895529 | 0.638262741 |
| homeostatic | 9dpa | 284.5000949 | 141.3388873 | 212.9194911 | -1.013324496 |
| homeostatic | 9dpa | 1198.412877 | 717.2526982 | 957.8327875 | -0.740051383 |
| homeostatic | 9dpa | 572.4124948 | 666.016511 | 619.2145029 | 0.219287593 |
| homeostatic | 9dpa | 589.5746684 | 1067.543263 | 828.5589659 | 0.8570743 |
| homeostatic | 9dpa | 302.1380444 | 231.4050585 | 266.7715514 | -0.388374973 |
| homeostatic | 9dpa | 31.12827736 | 0 | 15.56413868 | -7.490547688 |
| homeostatic | 9dpa | 162.0547787 | 249.4413094 | 205.7480441 | 0.619943415 |
| homeostatic | 9dpa | 87.12562257 | 59.20952141 | 73.16757199 | -0.553546749 |
| homeostatic | 9dpa | 31.11244855 | 0 | 15.55622428 | -7.489816283 |

| | | | | | |
|---|---|---|---|---|---|
| homeostatic | 9dpa | 69.44037869 | 151.1382269 | 110.2893028 | 1.118945828 |
| homeostatic | 9dpa | 854.1761725 | 955.6289939 | 904.9025832 | 0.164879436 |
| homeostatic | 9dpa | 899.530464 | 1225.137461 | 1062.333963 | 0.445554904 |
| homeostatic | 9dpa | 0 | 34.19104074 | 17.09552037 | 7.484606068 |
| homeostatic | 9dpa | 28.82668581 | 2.634950293 | 15.73081805 | -3.459158191 |
| homeostatic | 9dpa | 37.84492224 | 54.0594351 | 45.95217867 | 0.511858028 |
| homeostatic | 9dpa | 98.41371529 | 24.58459034 | 61.49915281 | -1.998940432 |
| homeostatic | 9dpa | 30.74035344 | 68.72719256 | 49.733773 | 1.166581041 |
| homeostatic | 9dpa | 41.60984233 | 16.85153673 | 29.23068953 | -1.272785947 |
| homeostatic | 9dpa | 1349.33291 | 1786.379307 | 1567.856108 | 0.405387211 |
| homeostatic | 9dpa | 278.5078488 | 362.1210116 | 320.3144302 | 0.380085954 |
| homeostatic | 9dpa | 91.85797294 | 68.69050241 | 80.27423768 | -0.420414072 |
| homeostatic | 9dpa | 161.7351587 | 113.8984804 | 137.8168195 | -0.508203567 |
| homeostatic | 9dpa | 73.80357909 | 190.4886043 | 132.1460917 | 1.364615331 |
| homeostatic | 9dpa | 30.86076583 | 0 | 15.43038292 | -7.478266284 |
| homeostatic | 9dpa | 77.72103606 | 123.8817191 | 100.8013776 | 0.678262988 |
| homeostatic | 9dpa | 55.65951154 | 104.485948 | 80.07272977 | 0.909714474 |
| homeostatic | 9dpa | 49.67376611 | 28.92332973 | 39.29854792 | -0.766883771 |
| homeostatic | 9dpa | 30.811424 | 0 | 15.405712 | -7.476016604 |
| homeostatic | 9dpa | 30.8013157 | 0 | 15.40065785 | -7.475949005 |
| homeostatic | 9dpa | 51.49541642 | 4.060944273 | 27.77818034 | -3.671882309 |
| homeostatic | 9dpa | 190.5692916 | 134.9682032 | 162.7687474 | -0.488317717 |
| homeostatic | 9dpa | 49.0459782 | 29.69913171 | 39.37255495 | -0.732866803 |
| homeostatic | 9dpa | 51.37613684 | 30.57665873 | 40.97639779 | -0.725755161 |
| homeostatic | 9dpa | 547.8909819 | 673.7223881 | 610.806685 | 0.300263172 |
| homeostatic | 9dpa | 57.1829444 | 80.38609067 | 68.78451754 | 0.484699864 |
| homeostatic | 9dpa | 33.84719856 | 4.964605096 | 19.40590183 | -2.73747016 |
| homeostatic | 9dpa | 469.2882455 | 408.3515134 | 438.8198794 | -0.198964527 |
| homeostatic | 9dpa | 30.69363807 | 0 | 15.34681903 | -7.470842161 |
| homeostatic | 9dpa | 0 | 33.81624532 | 16.90812266 | 7.469842854 |
| homeostatic | 9dpa | 0 | 33.81348215 | 16.90674108 | 7.469328348 |
| homeostatic | 9dpa | 339.8620033 | 183.1912086 | 261.5266059 | -0.888758697 |
| homeostatic | 9dpa | 852.1819452 | 954.6653195 | 903.4236323 | 0.162909018 |
| homeostatic | 9dpa | 33.73297765 | 17.27649135 | 25.5047345 | -0.937535507 |
| homeostatic | 9dpa | 411.4119544 | 270.4352032 | 340.9235788 | -0.603743526 |
| homeostatic | 9dpa | 172.71231 | 334.0953259 | 253.403818 | 0.952106542 |
| homeostatic | 9dpa | 0 | 33.76094342 | 16.88047171 | 7.466587432 |
| homeostatic | 9dpa | 30.62100846 | 0 | 15.31050423 | -7.467294478 |
| homeostatic | 9dpa | 30.62100846 | 0 | 15.31050423 | -7.467294478 |
| homeostatic | 9dpa | 30.62100846 | 0 | 15.31050423 | -7.467294478 |
| homeostatic | 9dpa | 158.0455906 | 108.1082627 | 133.0769266 | -0.546347837 |
| homeostatic | 9dpa | 0 | 33.72748576 | 16.86374288 | 7.465604288 |
| homeostatic | 9dpa | 228.7295906 | 147.5130206 | 188.1213056 | -0.638291194 |
| homeostatic | 9dpa | 12.16906006 | 35.95925235 | 24.0641562 | 1.575418604 |
| homeostatic | 9dpa | 0 | 33.70952721 | 16.8547636 | 7.464316659 |

| | | | | | |
|---|---|---|---|---|---|
| homeostatic | 9dpa | 0 | 33.67499026 | 16.83749513 | 7.464086431 |
| homeostatic | 9dpa | 65.17591825 | 88.20177927 | 76.68884876 | 0.443124221 |
| homeostatic | 9dpa | 98.88826293 | 76.43699947 | 87.6626312 | -0.37456574 |
| homeostatic | 9dpa | 207.8354674 | 147.1608345 | 177.498151 | -0.502293234 |
| homeostatic | 9dpa | 30.55514176 | 0 | 15.27757088 | -7.4637342 |
| homeostatic | 9dpa | 419.5494453 | 484.3621897 | 451.9558175 | 0.204648573 |
| homeostatic | 9dpa | 110.0630498 | 73.72244997 | 91.89274988 | -0.584346419 |
| homeostatic | 9dpa | 146.6624745 | 202.1773546 | 174.4199146 | 0.459448071 |
| homeostatic | 9dpa | 96.54291235 | 62.41660575 | 79.47975905 | -0.618254089 |
| homeostatic | 9dpa | 3741.243562 | 4168.831804 | 3955.037683 | 0.157092978 |
| homeostatic | 9dpa | 64.91534751 | 33.9115189 | 49.41343321 | -0.939811543 |
| homeostatic | 9dpa | 109.1418823 | 85.47430955 | 97.30809595 | -0.354882573 |
| homeostatic | 9dpa | 1075.531754 | 810.9651154 | 943.2484348 | -0.40591538 |
| homeostatic | 9dpa | 222.7340665 | 265.5684724 | 244.1512694 | 0.261676378 |
| homeostatic | 9dpa | 5756.251401 | 4800.146945 | 5278.199173 | -0.262457329 |
| homeostatic | 9dpa | 178.6933189 | 296.8882674 | 237.7907932 | 0.729621172 |
| homeostatic | 9dpa | 133.2931871 | 78.85709815 | 106.0751426 | -0.76074768 |
| homeostatic | 9dpa | 507.4752856 | 564.5911244 | 536.033205 | 0.155970208 |
| homeostatic | 9dpa | 196.991902 | 161.3026749 | 179.1472885 | -0.28985331 |
| homeostatic | 9dpa | 30.34110334 | 0 | 15.17055167 | -7.453760706 |
| homeostatic | 9dpa | 303.9514723 | 142.2681862 | 223.1098292 | -1.091681486 |
| homeostatic | 9dpa | 30.29179711 | 0 | 15.14589856 | -7.451783151 |
| homeostatic | 9dpa | 1395.934431 | 1196.084585 | 1296.009508 | -0.224479437 |
| homeostatic | 9dpa | 32.88849619 | 73.65675956 | 53.27262787 | 1.166995342 |
| homeostatic | 9dpa | 237.9853597 | 286.278932 | 262.1321459 | 0.265285082 |
| homeostatic | 9dpa | 142.0452106 | 172.7514856 | 157.3983481 | 0.283331821 |
| homeostatic | 9dpa | 186.255154 | 127.7320469 | 156.9936004 | -0.541995578 |
| homeostatic | 9dpa | 30.27868682 | 0 | 15.13934341 | -7.450618572 |
| homeostatic | 9dpa | 0 | 33.35995962 | 16.67997981 | 7.449510536 |
| homeostatic | 9dpa | 13.16767584 | 50.23540615 | 31.701541 | 1.927606297 |
| homeostatic | 9dpa | 47.49621609 | 22.48453456 | 34.99037533 | -1.091946501 |
| homeostatic | 9dpa | 1375.026425 | 1578.700719 | 1476.863572 | 0.20078279 |
| homeostatic | 9dpa | 30.20652393 | 0 | 15.10326197 | -7.44736898 |
| homeostatic | 9dpa | 103.7748025 | 38.32462167 | 71.04971207 | -1.429472734 |
| homeostatic | 9dpa | 366.939276 | 485.814563 | 426.3769195 | 0.406746574 |
| homeostatic | 9dpa | 73.3911119 | 54.96696174 | 64.17903682 | -0.41538862 |
| homeostatic | 9dpa | 183.6754992 | 83.77056675 | 133.723033 | -1.136776245 |
| homeostatic | 9dpa | 120.3761901 | 94.67463156 | 107.5254108 | -0.345919435 |
| homeostatic | 9dpa | 265.1137894 | 407.9768114 | 336.5453004 | 0.623765613 |
| homeostatic | 9dpa | 62.0543413 | 40.13267097 | 51.09350613 | -0.629819864 |
| homeostatic | 9dpa | 156.6658805 | 118.6877182 | 137.6767993 | -0.400941917 |
| homeostatic | 9dpa | 41.91658964 | 5.626796575 | 23.77169311 | -2.900607627 |
| homeostatic | 9dpa | 903.5508974 | 1047.353709 | 975.4523034 | 0.214587535 |
| homeostatic | 9dpa | 1605.947957 | 1864.740553 | 1735.344255 | 0.21713223 |
| homeostatic | 9dpa | 0 | 33.17671393 | 16.58835697 | 7.442307427 |

| | | | | | |
|---|---|---|---|---|---|
| homeostatic | 9dpa | 30.11899322 | 0 | 15.05949661 | -7.443106048 |
| homeostatic | 9dpa | 30.11213482 | 0 | 15.05606741 | -7.442823748 |
| homeostatic | 9dpa | 42.16027275 | 181.696787 | 111.9285299 | 2.105724492 |
| homeostatic | 9dpa | 0 | 33.149747 | 16.5748735 | 7.440229717 |
| homeostatic | 9dpa | 30.06376902 | 0 | 15.03188451 | -7.440513207 |
| homeostatic | 9dpa | 147.4033984 | 249.0982399 | 198.2508191 | 0.759255973 |
| homeostatic | 9dpa | 27.22202406 | 61.26737454 | 44.2446993 | 1.174612222 |
| homeostatic | 9dpa | 200.3377296 | 161.81749 | 181.0776098 | -0.307653693 |
| homeostatic | 9dpa | 340.6918633 | 241.2406759 | 290.9662696 | -0.499662288 |
| homeostatic | 9dpa | 1322.181172 | 1126.840764 | 1224.510968 | -0.228560464 |
| homeostatic | 9dpa | 36.1475008 | 65.67592162 | 50.91171121 | 0.858843788 |
| homeostatic | 9dpa | 30.96789437 | 110.2076469 | 70.58777061 | 1.833177841 |
| homeostatic | 9dpa | 831.8253613 | 736.6697889 | 784.2475751 | -0.176676544 |
| homeostatic | 9dpa | 0 | 33.0132949 | 16.50664745 | 7.435605647 |
| homeostatic | 9dpa | 29.94455909 | 0 | 14.97227955 | -7.435055735 |
| homeostatic | 9dpa | 90.39813 | 227.9233367 | 159.1607334 | 1.332215764 |
| homeostatic | 9dpa | 105.5494276 | 59.73029248 | 82.63986003 | -0.826149676 |
| homeostatic | 9dpa | 29.86966835 | 0 | 14.93483418 | -7.431717832 |
| homeostatic | 9dpa | 28.2440184 | 122.5847271 | 75.41437274 | 2.117405178 |
| homeostatic | 9dpa | 29.87187667 | 0 | 14.93593833 | -7.43140219 |
| homeostatic | 9dpa | 29.87068603 | 0 | 14.93534301 | -7.43120313 |
| homeostatic | 9dpa | 60.98212126 | 43.40581704 | 52.19396915 | -0.496549268 |
| homeostatic | 9dpa | 624.498725 | 463.138255 | 543.81849 | -0.428082015 |
| homeostatic | 9dpa | 0 | 32.89255805 | 16.44627903 | 7.430042301 |
| homeostatic | 9dpa | 0 | 32.86767585 | 16.43383792 | 7.429037319 |
| homeostatic | 9dpa | 29.8215473 | 0 | 14.91077365 | -7.429380614 |
| homeostatic | 9dpa | 124.025934 | 12.80143089 | 68.41368247 | -3.273088448 |
| homeostatic | 9dpa | 36.09738719 | 58.93514158 | 47.51626438 | 0.709517812 |
| homeostatic | 9dpa | 369.6026152 | 309.5182563 | 339.5604357 | -0.252460527 |
| homeostatic | 9dpa | 39.83104735 | 106.7266634 | 73.27885537 | 1.422385678 |
| homeostatic | 9dpa | 29.72313878 | 0 | 14.86156939 | -7.423896487 |
| homeostatic | 9dpa | 29.70818935 | 0 | 14.85409468 | -7.423173238 |
| homeostatic | 9dpa | 40.20509573 | 18.9250529 | 29.56507432 | -1.090549552 |
| homeostatic | 9dpa | 87.05995745 | 45.99786986 | 66.52891366 | -0.929764408 |
| homeostatic | 9dpa | 20.84887344 | 61.91578764 | 41.38233054 | 1.565228099 |
| homeostatic | 9dpa | 0 | 32.59713977 | 16.29856989 | 7.416471775 |
| homeostatic | 9dpa | 0 | 32.540812 | 16.270406 | 7.414829868 |
| homeostatic | 9dpa | 0 | 32.53260221 | 16.2663011 | 7.414496662 |
| homeostatic | 9dpa | 29.53247027 | 0 | 14.76623513 | -7.41525863 |
| homeostatic | 9dpa | 144.7586015 | 195.7358951 | 170.2472483 | 0.431053435 |
| homeostatic | 9dpa | 1221.185579 | 1099.930154 | 1160.557867 | -0.150066112 |
| homeostatic | 9dpa | 50.11669792 | 18.2277533 | 34.17222561 | -1.45523528 |
| homeostatic | 9dpa | 862.2799647 | 1023.302276 | 942.7911202 | 0.24725049 |
| homeostatic | 9dpa | 1352.329386 | 1527.806139 | 1440.067763 | 0.177631334 |
| homeostatic | 9dpa | 0 | 32.44689472 | 16.22344736 | 7.409859463 |

| | | | | | |
|---|---|---|---|---|---|
| homeostatic | 9dpa | 231.8033379 | 279.7755256 | 255.7894318 | 0.276212483 |
| homeostatic | 9dpa | 0 | 32.45589293 | 16.22794647 | 7.4094698 |
| homeostatic | 9dpa | 82.15721373 | 57.90179787 | 70.0295058 | -0.503446932 |
| homeostatic | 9dpa | 256.2049801 | 310.3592533 | 283.2821167 | 0.282685903 |
| homeostatic | 9dpa | 326.890999 | 230.198055 | 278.544527 | -0.505841344 |
| homeostatic | 9dpa | 29.42997565 | 0 | 14.71498782 | -7.409595985 |
| homeostatic | 9dpa | 168.4418961 | 47.74030017 | 108.0910981 | -1.814228204 |
| homeostatic | 9dpa | 204.7387718 | 249.2102225 | 226.9744971 | 0.286990168 |
| homeostatic | 9dpa | 106.9239345 | 68.7911555 | 87.857545 | -0.633473157 |
| homeostatic | 9dpa | 4.575988488 | 38.94854055 | 21.76226452 | 3.088045593 |
| homeostatic | 9dpa | 29.33800713 | 0 | 14.66900356 | -7.405554295 |
| homeostatic | 9dpa | 805.6331865 | 1102.795727 | 954.2144567 | 0.454789493 |
| homeostatic | 9dpa | 212.5961651 | 153.6528991 | 183.1245321 | -0.468909083 |
| homeostatic | 9dpa | 141.9188513 | 19.00159003 | 80.46022068 | -2.896061762 |
| homeostatic | 9dpa | 106.6763003 | 134.1194347 | 120.3978675 | 0.332839064 |
| homeostatic | 9dpa | 730.0770926 | 932.642959 | 831.3600258 | 0.355335129 |
| homeostatic | 9dpa | 253.9645696 | 198.2078496 | 226.0862096 | -0.365219146 |
| homeostatic | 9dpa | 90.95455605 | 21.46034976 | 56.20745291 | -2.082165617 |
| homeostatic | 9dpa | 29.2592702 | 0 | 14.6296351 | -7.40177337 |
| homeostatic | 9dpa | 230.8207386 | 382.7713032 | 306.7960209 | 0.72866887 |
| homeostatic | 9dpa | 0 | 32.23976679 | 16.11988339 | 7.400516251 |
| homeostatic | 9dpa | 29.19317083 | 0 | 14.59658541 | -7.398670156 |
| homeostatic | 9dpa | 174.8417431 | 132.0168569 | 153.4293 | -0.40316292 |
| homeostatic | 9dpa | 2881.511891 | 4208.933444 | 3545.222668 | 0.546469044 |
| homeostatic | 9dpa | 29.17990205 | 0 | 14.58995102 | -7.397276731 |
| homeostatic | 9dpa | 29.15678282 | 0 | 14.57839141 | -7.39643261 |
| homeostatic | 9dpa | 169.3266387 | 205.4467585 | 187.3866986 | 0.278120534 |
| homeostatic | 9dpa | 143.1179863 | 259.937953 | 201.5279697 | 0.86400924 |
| homeostatic | 9dpa | 0 | 32.08823166 | 16.04411583 | 7.393123745 |
| homeostatic | 9dpa | 0 | 32.08823166 | 16.04411583 | 7.393123745 |
| homeostatic | 9dpa | 0 | 32.08823166 | 16.04411583 | 7.393123745 |
| homeostatic | 9dpa | 0 | 32.06606769 | 16.03303385 | 7.392261377 |
| homeostatic | 9dpa | 7.734325117 | 59.84161989 | 33.7879725 | 2.947048401 |
| homeostatic | 9dpa | 1649.985221 | 2003.781104 | 1826.883162 | 0.28026864 |
| homeostatic | 9dpa | 54.42468803 | 22.5228537 | 38.47377086 | -1.273203656 |
| homeostatic | 9dpa | 21.11948112 | 39.75671011 | 30.43809562 | 0.916641487 |
| homeostatic | 9dpa | 443.369681 | 716.2828988 | 579.8262899 | 0.69112391 |
| homeostatic | 9dpa | 180.6403649 | 99.53985792 | 140.0901114 | -0.863395282 |
| homeostatic | 9dpa | 55.16257411 | 38.54002753 | 46.85130082 | -0.510198191 |
| homeostatic | 9dpa | 417.1809248 | 269.0122221 | 343.0965735 | -0.629552032 |
| homeostatic | 9dpa | 70.66103631 | 48.28669581 | 59.47386606 | -0.559902265 |
| homeostatic | 9dpa | 593.8233285 | 452.8552449 | 523.3392867 | -0.3901715 |
| homeostatic | 9dpa | 73.80961466 | 30.92265745 | 52.36613605 | -1.240392287 |
| homeostatic | 9dpa | 15414.77097 | 19382.87669 | 17398.82383 | 0.33049448 |
| homeostatic | 9dpa | 45.38925376 | 89.6879414 | 67.53859758 | 0.977706507 |

| | | | | | |
|---|---|---|---|---|---|
| homeostatic | 9dpa | 0 | 31.85328029 | 15.92664014 | 7.383168104 |
| homeostatic | 9dpa | 58.00151421 | 39.23159382 | 48.61655401 | -0.559593533 |
| homeostatic | 9dpa | 28.88436823 | 0 | 14.44218412 | -7.38293715 |
| homeostatic | 9dpa | 137.9422039 | 43.08539621 | 90.51380005 | -1.680967439 |
| homeostatic | 9dpa | 79.83799918 | 58.15114611 | 68.99457264 | -0.474173232 |
| homeostatic | 9dpa | 189.8314103 | 144.2584326 | 167.0449214 | -0.397764755 |
| homeostatic | 9dpa | 50.16222642 | 30.15825999 | 40.16024321 | -0.735986474 |
| homeostatic | 9dpa | 28.79459613 | 0 | 14.39729806 | -7.378265009 |
| homeostatic | 9dpa | 28.78778111 | 0 | 14.39389056 | -7.378118959 |
| homeostatic | 9dpa | 344066.1691 | 240940.3219 | 292503.2455 | -0.51401409 |
| homeostatic | 9dpa | 129.2882087 | 86.51977368 | 107.9039912 | -0.571667999 |
| homeostatic | 9dpa | 51.27888523 | 112.0690877 | 81.67398646 | 1.127023908 |
| homeostatic | 9dpa | 28.75231638 | 0 | 14.37615819 | -7.376594957 |
| homeostatic | 9dpa | 299.0139338 | 261.1281264 | 280.0710301 | -0.192730205 |
| homeostatic | 9dpa | 48.72921786 | 27.27655702 | 38.00288744 | -0.852491912 |
| homeostatic | 9dpa | 79.75551755 | 119.0950803 | 99.42529894 | 0.574730539 |
| homeostatic | 9dpa | 72.42299335 | 41.13364938 | 56.77832136 | -0.82312577 |
| homeostatic | 9dpa | 44.07581301 | 22.26483173 | 33.17032237 | -0.985608562 |
| homeostatic | 9dpa | 44.07581301 | 22.26483173 | 33.17032237 | -0.985608562 |
| homeostatic | 9dpa | 21.30069294 | 36.94828461 | 29.12448878 | 0.771432673 |
| homeostatic | 9dpa | 487.989781 | 1137.652636 | 812.8212083 | 1.221158645 |
| homeostatic | 9dpa | 931.4024918 | 1174.017878 | 1052.710185 | 0.335083314 |
| homeostatic | 9dpa | 0 | 31.56742933 | 15.78371466 | 7.37104276 |
| homeostatic | 9dpa | 28.65400159 | 0 | 14.32700079 | -7.371752815 |
| homeostatic | 9dpa | 44.31370707 | 74.8418608 | 59.57778393 | 0.752191216 |
| homeostatic | 9dpa | 28.60035541 | 0 | 14.30017771 | -7.368639567 |
| homeostatic | 9dpa | 177.364628 | 101.5898502 | 139.4772391 | -0.801415744 |
| homeostatic | 9dpa | 0 | 31.46958326 | 15.73479163 | 7.365591403 |
| homeostatic | 9dpa | 0 | 31.45117344 | 15.72558672 | 7.365401461 |
| homeostatic | 9dpa | 24678.47783 | 29246.56588 | 26962.52186 | 0.245022732 |
| homeostatic | 9dpa | 81.02122302 | 118.0634038 | 99.54231341 | 0.537303996 |
| homeostatic | 9dpa | 130.3758909 | 180.611296 | 155.4935934 | 0.476213767 |
| homeostatic | 9dpa | 28.50864469 | 0 | 14.25432235 | -7.364333722 |
| homeostatic | 9dpa | 2272.824693 | 1797.243466 | 2035.034079 | -0.338710739 |
| homeostatic | 9dpa | 34.77563829 | 66.83520155 | 50.80541992 | 0.931866482 |
| homeostatic | 9dpa | 0 | 31.35069832 | 15.67534916 | 7.36129685 |
| homeostatic | 9dpa | 17.59809555 | 77.43288638 | 47.51549096 | 2.132748309 |
| homeostatic | 9dpa | 2262.154034 | 1899.14675 | 2080.650392 | -0.253353393 |
| homeostatic | 9dpa | 77.49906294 | 143.5194785 | 110.5092707 | 0.887336757 |
| homeostatic | 9dpa | 325.9587036 | 184.5781529 | 255.2684283 | -0.821676236 |
| homeostatic | 9dpa | 200.8179127 | 96.2963236 | 148.5571182 | -1.055560598 |
| homeostatic | 9dpa | 28.3996933 | 0 | 14.19984665 | -7.358563011 |
| homeostatic | 9dpa | 53.31983121 | 30.17433861 | 41.74708491 | -0.838784547 |
| homeostatic | 9dpa | 203.3683954 | 148.3849514 | 175.8766734 | -0.459589417 |
| homeostatic | 9dpa | 88.03264539 | 59.16598567 | 73.59931553 | -0.567492926 |

| | | | | | |
|---|---|---|---|---|---|
| homeostatic | 9dpa | 1981.206267 | 1540.300296 | 1760.753282 | -0.362708216 |
| homeostatic | 9dpa | 25.55566885 | 38.0693107 | 31.81248978 | 0.563889449 |
| homeostatic | 9dpa | 80.21483275 | 44.72776399 | 62.47129837 | -0.851914625 |
| homeostatic | 9dpa | 194.3172916 | 147.4241394 | 170.8707155 | -0.386187812 |
| homeostatic | 9dpa | 1891.720074 | 2137.215485 | 2014.467779 | 0.17770858 |
| homeostatic | 9dpa | 23.98848485 | 41.21539929 | 32.60194207 | 0.779794034 |
| homeostatic | 9dpa | 614.6047589 | 489.4541793 | 552.0294691 | -0.331269039 |
| homeostatic | 9dpa | 53.05545795 | 31.43995652 | 42.24770723 | -0.74746808 |
| homeostatic | 9dpa | 736.6346642 | 618.9597436 | 677.7972039 | -0.254257651 |
| homeostatic | 9dpa | 157.8806116 | 124.7956108 | 141.3381112 | -0.328436225 |
| homeostatic | 9dpa | 1022.952525 | 893.3805788 | 958.1665519 | -0.19504829 |
| homeostatic | 9dpa | 64.02700981 | 47.88082913 | 55.95391947 | -0.432200544 |
| homeostatic | 9dpa | 164.991577 | 237.4786406 | 201.2351088 | 0.526453281 |
| homeostatic | 9dpa | 248.3816852 | 365.2698 | 306.8257426 | 0.554240594 |
| homeostatic | 9dpa | 316.550146 | 69.17615841 | 192.8631522 | -2.191716283 |
| homeostatic | 9dpa | 1499.588292 | 2024.770949 | 1762.17962 | 0.432323577 |
| homeostatic | 9dpa | 382.3785139 | 224.3709152 | 303.3747146 | -0.767091057 |
| homeostatic | 9dpa | 287.2739791 | 357.6294809 | 322.45173 | 0.321614817 |
| homeostatic | 9dpa | 46.80456385 | 62.7253959 | 54.76497988 | 0.41799216 |
| homeostatic | 9dpa | 134.5053235 | 274.3221412 | 204.4137324 | 1.026508124 |
| homeostatic | 9dpa | 264.6378525 | 140.6195627 | 202.6287076 | -0.915850852 |
| homeostatic | 9dpa | 28.13721684 | 0 | 14.06860842 | -7.345018552 |
| homeostatic | 9dpa | 111.6222964 | 28.67917332 | 70.15073488 | -1.956806216 |
| homeostatic | 9dpa | 70.90569706 | 96.08079654 | 83.4932468 | 0.442957126 |
| homeostatic | 9dpa | 24.02422333 | 43.79524836 | 33.90973584 | 0.862157797 |
| homeostatic | 9dpa | 110.1798405 | 133.0515529 | 121.6156967 | 0.279614819 |
| homeostatic | 9dpa | 135.2481429 | 185.1246387 | 160.1863908 | 0.445818363 |
| homeostatic | 9dpa | 147.4943333 | 98.04207543 | 122.7682044 | -0.591120616 |
| homeostatic | 9dpa | 1947.189027 | 2673.748677 | 2310.468852 | 0.457566762 |
| homeostatic | 9dpa | 28.05856906 | 0 | 14.02928453 | -7.34109706 |
| homeostatic | 9dpa | 23.55535095 | 4.133436666 | 13.84439381 | -2.508596069 |
| homeostatic | 9dpa | 28.03714837 | 0 | 14.01857418 | -7.339634127 |
| homeostatic | 9dpa | 192.1366508 | 228.899279 | 210.5179649 | 0.257346563 |
| homeostatic | 9dpa | 0 | 30.84999472 | 15.42499736 | 7.337616857 |
| homeostatic | 9dpa | 144.0475547 | 206.7812082 | 175.4143815 | 0.519218796 |
| homeostatic | 9dpa | 303.2428621 | 265.2957102 | 284.2692861 | -0.195820212 |
| homeostatic | 9dpa | 197.0558535 | 42.2576077 | 119.6567306 | -2.221210093 |
| homeostatic | 9dpa | 382.3569288 | 514.9152227 | 448.6360757 | 0.431644413 |
| homeostatic | 9dpa | 129.1170106 | 195.8193637 | 162.4681872 | 0.598904117 |
| homeostatic | 9dpa | 551.2479262 | 730.7479155 | 640.9979208 | 0.404910843 |
| homeostatic | 9dpa | 0 | 30.74828927 | 15.37414463 | 7.331910427 |
| homeostatic | 9dpa | 27.88933318 | 0 | 13.94466659 | -7.332704325 |
| homeostatic | 9dpa | 40.11915481 | 22.44691901 | 31.28303691 | -0.869551424 |
| homeostatic | 9dpa | 89.09246153 | 65.9935919 | 77.54302672 | -0.43608254 |
| homeostatic | 9dpa | 110.7170853 | 34.82530957 | 72.77119744 | -1.673757178 |

| | | | | | |
|---|---|---|---|---|---|
| homeostatic | 9dpa | 27.88134177 | 0 | 13.94067089 | -7.332082351 |
| homeostatic | 9dpa | 27.88134177 | 0 | 13.94067089 | -7.332082351 |
| homeostatic | 9dpa | 964.8744271 | 1233.262709 | 1099.068568 | 0.354336319 |
| homeostatic | 9dpa | 27.8550011 | 0 | 13.92750055 | -7.33093384 |
| homeostatic | 9dpa | 237.1032484 | 166.1025817 | 201.602915 | -0.51400616 |
| homeostatic | 9dpa | 0 | 30.688377 | 15.3441885 | 7.329178334 |
| homeostatic | 9dpa | 129.0832366 | 42.53786041 | 85.81054848 | -1.590236269 |
| homeostatic | 9dpa | 2533.83462 | 2222.828663 | 2378.331641 | -0.189207026 |
| homeostatic | 9dpa | 174.1364876 | 131.0726997 | 152.6045936 | -0.402783557 |
| homeostatic | 9dpa | 184.4166184 | 152.3535635 | 168.385091 | -0.286884717 |
| homeostatic | 9dpa | 72.78974166 | 56.62845793 | 64.7090998 | -0.374491982 |
| homeostatic | 9dpa | 2848.380718 | 3510.292423 | 3179.336571 | 0.301717014 |
| homeostatic | 9dpa | 35.79207166 | 84.67380729 | 60.23293948 | 1.240600792 |
| homeostatic | 9dpa | 27.79323041 | 0 | 13.89661521 | -7.327018089 |
| homeostatic | 9dpa | 76.55321289 | 98.87436589 | 87.71378939 | 0.380295168 |
| homeostatic | 9dpa | 27.78883352 | 0 | 13.89441676 | -7.326790947 |
| homeostatic | 9dpa | 27.77767147 | 0 | 13.88883574 | -7.326727799 |
| homeostatic | 9dpa | 42.8082763 | 64.78861513 | 53.79844571 | 0.584355453 |
| homeostatic | 9dpa | 152.4165728 | 98.20835909 | 125.312466 | -0.642590486 |
| homeostatic | 9dpa | 55.8619068 | 39.66994747 | 47.76592714 | -0.49191128 |
| homeostatic | 9dpa | 243.8951207 | 102.1219907 | 173.0085557 | -1.257233263 |
| homeostatic | 9dpa | 22.8490653 | 37.31856916 | 30.08381723 | 0.694294884 |
| homeostatic | 9dpa | 401.7497771 | 284.3459438 | 343.0478605 | -0.502173604 |
| homeostatic | 9dpa | 27.71005808 | 0 | 13.85502904 | -7.323364054 |
| homeostatic | 9dpa | 1726.39344 | 2133.479885 | 1929.936663 | 0.304429001 |
| homeostatic | 9dpa | 164.9590763 | 74.51082048 | 119.7349484 | -1.153353707 |
| homeostatic | 9dpa | 0 | 30.52141041 | 15.2607052 | 7.321296566 |
| homeostatic | 9dpa | 1201.394424 | 998.6260751 | 1100.01025 | -0.265432716 |
| homeostatic | 9dpa | 0 | 30.49823881 | 15.2491194 | 7.320394824 |
| homeostatic | 9dpa | 0 | 30.49823881 | 15.2491194 | 7.320394824 |
| homeostatic | 9dpa | 470.0382894 | 706.4535319 | 588.2459106 | 0.589138138 |
| homeostatic | 9dpa | 120.8599208 | 59.60160232 | 90.23076155 | -1.022432166 |
| homeostatic | 9dpa | 5.094321405 | 40.18643358 | 22.64037749 | 2.984260081 |
| homeostatic | 9dpa | 10000.29808 | 11458.69018 | 10729.49413 | 0.196574605 |
| homeostatic | 9dpa | 595.950748 | 524.0383078 | 559.9945279 | -0.184739511 |
| homeostatic | 9dpa | 27.65527548 | 0 | 13.82763774 | -7.320027833 |
| homeostatic | 9dpa | 127.3277797 | 41.04691627 | 84.18734798 | -1.62974585 |
| homeostatic | 9dpa | 19.18500778 | 71.21752246 | 45.20126512 | 1.893520851 |
| homeostatic | 9dpa | 27.60400745 | 0 | 13.80200372 | -7.31766647 |
| homeostatic | 9dpa | 116.748823 | 175.3790114 | 146.0639172 | 0.583878855 |
| homeostatic | 9dpa | 439.9547723 | 1624.228216 | 1032.091494 | 1.884153584 |
| homeostatic | 9dpa | 116.1194593 | 57.14734778 | 86.63340353 | -1.018219272 |
| homeostatic | 9dpa | 412.4465862 | 508.3965548 | 460.4215705 | 0.302250823 |
| homeostatic | 9dpa | 118.372157 | 146.1282664 | 132.2502117 | 0.3044863 |
| homeostatic | 9dpa | 22.11645501 | 81.51683957 | 51.81664729 | 1.882288567 |

| | | | | | |
|---|---|---|---|---|---|
| homeostatic | 9dpa | 3911.307112 | 4683.327594 | 4297.317353 | 0.26027759 |
| homeostatic | 9dpa | 171.9927799 | 220.3056464 | 196.1492131 | 0.35793493 |
| homeostatic | 9dpa | 121.6121193 | 177.1506869 | 149.3814031 | 0.537045836 |
| homeostatic | 9dpa | 86.26663004 | 118.9627719 | 102.614701 | 0.460800076 |
| homeostatic | 9dpa | 254.2177244 | 372.5074083 | 313.3625664 | 0.55329621 |
| homeostatic | 9dpa | 5157.379158 | 5758.231671 | 5457.805415 | 0.159558063 |
| homeostatic | 9dpa | 391.2780548 | 260.1449903 | 325.7115225 | -0.589971166 |
| homeostatic | 9dpa | 27.462523 | 0 | 13.7312615 | -7.310583776 |
| homeostatic | 9dpa | 40.66318974 | 59.78321119 | 50.22320046 | 0.547120366 |
| homeostatic | 9dpa | 126.111555 | 161.5518503 | 143.8317027 | 0.350885277 |
| homeostatic | 9dpa | 20.71485932 | 49.14195926 | 34.92840929 | 1.249106837 |
| homeostatic | 9dpa | 0 | 30.21034906 | 15.10517453 | 7.307886158 |
| homeostatic | 9dpa | 68.39173201 | 49.33471109 | 58.86322155 | -0.476508185 |
| homeostatic | 9dpa | 57.84621404 | 106.5000682 | 82.17314113 | 0.877832405 |
| homeostatic | 9dpa | 56.72965639 | 18.4552766 | 37.59246649 | -1.633436752 |
| homeostatic | 9dpa | 2773.50283 | 2211.409074 | 2492.455952 | -0.325738982 |
| homeostatic | 9dpa | 267.9885077 | 327.4307162 | 297.709612 | 0.290951758 |
| homeostatic | 9dpa | 0 | 30.06841289 | 15.03420645 | 7.30071358 |
| homeostatic | 9dpa | 391.6052442 | 489.922919 | 440.7640816 | 0.321291474 |
| homeostatic | 9dpa | 207.5530677 | 1315.546984 | 761.5500259 | 2.664261747 |
| homeostatic | 9dpa | 27.22976798 | 0 | 13.61488399 | -7.297463707 |
| homeostatic | 9dpa | 27.22361233 | 0 | 13.61180616 | -7.297138752 |
| homeostatic | 9dpa | 862.7834894 | 1195.66642 | 1029.224954 | 0.470734853 |
| homeostatic | 9dpa | 27.20954228 | 0 | 13.60477114 | -7.296395889 |
| homeostatic | 9dpa | 102.7909845 | 60.04631378 | 81.41864915 | -0.770159169 |
| homeostatic | 9dpa | 48.05386758 | 31.67708447 | 39.86547602 | -0.58023627 |
| homeostatic | 9dpa | 476.1363973 | 354.0663288 | 415.1013631 | -0.428226661 |
| homeostatic | 9dpa | 22.5435589 | 60.15102138 | 41.34729014 | 1.413842044 |
| homeostatic | 9dpa | 27.14617317 | 0 | 13.57308659 | -7.293268916 |
| homeostatic | 9dpa | 485.4472629 | 202.2521401 | 343.8497015 | -1.260672808 |
| homeostatic | 9dpa | 558.5444434 | 484.4376895 | 521.4910664 | -0.204969643 |
| homeostatic | 9dpa | 31.18615565 | 11.22975078 | 21.20795321 | -1.445769273 |
| homeostatic | 9dpa | 75.61972755 | 58.42657397 | 67.02315076 | -0.377153853 |
| homeostatic | 9dpa | 27.10117395 | 0 | 13.55058697 | -7.291147118 |
| homeostatic | 9dpa | 166.8413018 | 73.19646088 | 120.0188813 | -1.19346687 |
| homeostatic | 9dpa | 214.3043825 | 265.6025904 | 239.9534865 | 0.314247837 |
| homeostatic | 9dpa | 0 | 29.79116525 | 14.89558262 | 7.287674086 |
| homeostatic | 9dpa | 211.4836871 | 121.7893857 | 166.6365364 | -0.802477749 |
| homeostatic | 9dpa | 27.03356056 | 0 | 13.51678028 | -7.287703102 |
| homeostatic | 9dpa | 147.0685916 | 93.58849742 | 120.3285445 | -0.649049238 |
| homeostatic | 9dpa | 806.5659791 | 947.7124462 | 877.1392126 | 0.233217863 |
| homeostatic | 9dpa | 105.622479 | 151.7319277 | 128.6772033 | 0.524486681 |
| homeostatic | 9dpa | 738.1000978 | 1027.68051 | 882.890304 | 0.478384851 |
| homeostatic | 9dpa | 142.2878529 | 68.5800192 | 105.4339361 | -1.050891409 |
| homeostatic | 9dpa | 218.893545 | 282.0573247 | 250.4754349 | 0.365288213 |

| | | | | | |
|---|---|---|---|---|---|
| homeostatic | 9dpa | 0 | 29.75437932 | 14.87718966 | 7.284767904 |
| homeostatic | 9dpa | 0 | 29.75437932 | 14.87718966 | 7.284767904 |
| homeostatic | 9dpa | 180.5414908 | 133.2320582 | 156.8867745 | -0.447082179 |
| homeostatic | 9dpa | 26.98084603 | 0 | 13.49042301 | -7.284898481 |
| homeostatic | 9dpa | 71.39153591 | 90.40791055 | 80.89972323 | 0.348616004 |
| homeostatic | 9dpa | 112.6128488 | 78.99757121 | 95.80520999 | -0.519935307 |
| homeostatic | 9dpa | 510.7708215 | 753.1845142 | 631.9776679 | 0.562049174 |
| homeostatic | 9dpa | 381.6989761 | 450.2062346 | 415.9526053 | 0.237598384 |
| homeostatic | 9dpa | 0 | 29.67440454 | 14.83720227 | 7.280936435 |
| homeostatic | 9dpa | 14.6278749 | 29.30168045 | 21.96477768 | 1.017406696 |
| homeostatic | 9dpa | 26.91867233 | 0 | 13.45933617 | -7.281611067 |
| homeostatic | 9dpa | 49.59610966 | 74.30698763 | 61.95154865 | 0.584978885 |
| homeostatic | 9dpa | 646.8104207 | 557.0725791 | 601.9414999 | -0.220093922 |
| homeostatic | 9dpa | 456.0758555 | 561.7727396 | 508.9242976 | 0.298062579 |
| homeostatic | 9dpa | 117.8870562 | 12.92329231 | 65.40517428 | -3.199632579 |
| homeostatic | 9dpa | 35.50327586 | 20.21099987 | 27.85713787 | -0.80555743 |
| homeostatic | 9dpa | 0 | 29.569202 | 14.784601 | 7.276404689 |
| homeostatic | 9dpa | 76.17420186 | 42.73335168 | 59.45377677 | -0.82527156 |
| homeostatic | 9dpa | 133.9022102 | 201.2126998 | 167.557455 | 0.588279582 |
| homeostatic | 9dpa | 1286.401383 | 1135.698425 | 1211.049904 | -0.177874011 |
| homeostatic | 9dpa | 463.9620431 | 224.6685978 | 344.3153205 | -1.048298687 |
| homeostatic | 9dpa | 121.3173241 | 57.05278293 | 89.18505349 | -1.08557601 |
| homeostatic | 9dpa | 1396.131159 | 1241.783063 | 1318.957111 | -0.169578443 |
| homeostatic | 9dpa | 145.9188344 | 117.366613 | 131.6427237 | -0.320928802 |
| homeostatic | 9dpa | 0 | 29.44138292 | 14.72069146 | 7.269140628 |
| homeostatic | 9dpa | 46.73773482 | 11.2018379 | 28.96978636 | -2.045128269 |
| homeostatic | 9dpa | 0 | 29.42622617 | 14.71311308 | 7.268256265 |
| homeostatic | 9dpa | 55.11676374 | 33.44263998 | 44.27970186 | -0.712963533 |
| homeostatic | 9dpa | 0 | 29.39010902 | 14.69505451 | 7.267260789 |
| homeostatic | 9dpa | 26.6680643 | 0 | 13.33403215 | -7.267385959 |
| homeostatic | 9dpa | 26.65311487 | 0 | 13.32655743 | -7.266580221 |
| homeostatic | 9dpa | 78.80413232 | 57.27950644 | 68.04181938 | -0.459019124 |
| homeostatic | 9dpa | 65.9046048 | 132.1486791 | 99.02664194 | 0.998769667 |
| homeostatic | 9dpa | 3806.429409 | 3147.264811 | 3476.84711 | -0.274223423 |
| homeostatic | 9dpa | 0 | 29.29119553 | 14.64559777 | 7.261480962 |
| homeostatic | 9dpa | 0 | 29.29119553 | 14.64559777 | 7.261480962 |
| homeostatic | 9dpa | 26.54650529 | 0 | 13.27325265 | -7.261327716 |
| homeostatic | 9dpa | 163.3020087 | 220.8819275 | 192.0919681 | 0.438188327 |
| homeostatic | 9dpa | 307.5027877 | 347.8607406 | 327.6817641 | 0.181760462 |
| homeostatic | 9dpa | 38.23300393 | 72.64618555 | 55.43959474 | 0.915715899 |
| homeostatic | 9dpa | 137.7588091 | 113.4212848 | 125.5900469 | -0.28657869 |
| homeostatic | 9dpa | 137.7588091 | 113.4212848 | 125.5900469 | -0.28657869 |
| homeostatic | 9dpa | 137.7588091 | 113.4212848 | 125.5900469 | -0.28657869 |
| homeostatic | 9dpa | 137.7588091 | 113.4212848 | 125.5900469 | -0.28657869 |
| homeostatic | 9dpa | 46.31238243 | 1.233909949 | 23.77314619 | -5.236321172 |

| | | | | | |
|---|---|---|---|---|---|
| homeostatic | 9dpa | 112.4652039 | 64.11074619 | 88.28797504 | -0.809410301 |
| homeostatic | 9dpa | 290.0844941 | 233.649242 | 261.8668681 | -0.31180276 |
| homeostatic | 9dpa | 26.47128346 | 0 | 13.23564173 | -7.257196495 |
| homeostatic | 9dpa | 24.83445238 | 61.48289654 | 43.15867446 | 1.310650961 |
| homeostatic | 9dpa | 52.12151298 | 12.49706121 | 32.30928709 | -2.057969781 |
| homeostatic | 9dpa | 26.42467642 | 0 | 13.21233821 | -7.254665917 |
| homeostatic | 9dpa | 9.92143184 | 32.06581546 | 20.99362365 | 1.685709492 |
| homeostatic | 9dpa | 10.65308109 | 138.4709291 | 74.5620051 | 3.700272927 |
| homeostatic | 9dpa | 72.64527656 | 184.0208324 | 128.3330545 | 1.340149562 |
| homeostatic | 9dpa | 3.377806201 | 40.76269261 | 22.07024941 | 3.593057413 |
| homeostatic | 9dpa | 26.38258507 | 0 | 13.19129254 | -7.252035098 |
| homeostatic | 9dpa | 55.24432343 | 33.00345472 | 44.12388908 | -0.731306985 |
| homeostatic | 9dpa | 472.5009626 | 400.0390271 | 436.2699948 | -0.244922453 |
| homeostatic | 9dpa | 226.3804605 | 281.4002417 | 253.8903511 | 0.316441068 |
| homeostatic | 9dpa | 661.373156 | 734.7408744 | 698.0570152 | 0.154848791 |
| homeostatic | 9dpa | 26.32111308 | 0 | 13.16055654 | -7.248683551 |
| homeostatic | 9dpa | 26.30615753 | 0 | 13.15307876 | -7.248292499 |
| homeostatic | 9dpa | 34.07210482 | 49.57040412 | 41.82125447 | 0.530401287 |
| homeostatic | 9dpa | 113.310714 | 88.10766804 | 100.709191 | -0.359756308 |
| homeostatic | 9dpa | 113.310714 | 88.10766804 | 100.709191 | -0.359756308 |
| homeostatic | 9dpa | 40.61040933 | 5.460825399 | 23.03561737 | -2.899809834 |
| homeostatic | 9dpa | 7.423458853 | 46.3823753 | 26.90291708 | 2.638149343 |
| homeostatic | 9dpa | 229.4907904 | 80.42535139 | 154.9580709 | -1.512501292 |
| homeostatic | 9dpa | 0 | 28.91297749 | 14.45648875 | 7.243437191 |
| homeostatic | 9dpa | 1153.778476 | 1993.074414 | 1573.426445 | 0.789017897 |
| homeostatic | 9dpa | 193.6497288 | 151.926868 | 172.7882984 | -0.349806673 |
| homeostatic | 9dpa | 685.7604559 | 831.0734521 | 758.416954 | 0.276351547 |
| homeostatic | 9dpa | 0 | 28.88652885 | 14.44326442 | 7.241786605 |
| homeostatic | 9dpa | 76.4330835 | 34.29072077 | 55.36190213 | -1.150120532 |
| homeostatic | 9dpa | 0 | 28.81952259 | 14.40976129 | 7.239490863 |
| homeostatic | 9dpa | 203.9305864 | 152.9952579 | 178.4629222 | -0.420004165 |
| homeostatic | 9dpa | 278.4133546 | 185.4535445 | 231.9334496 | -0.58613515 |
| homeostatic | 9dpa | 534.540635 | 732.3115757 | 633.4261053 | 0.45519781 |
| homeostatic | 9dpa | 83.64013108 | 52.85738392 | 68.2487575 | -0.660794302 |
| homeostatic | 9dpa | 80.74323232 | 143.1776732 | 111.9604528 | 0.825566678 |
| homeostatic | 9dpa | 47.81178432 | 28.26768153 | 38.03973293 | -0.782849941 |
| homeostatic | 9dpa | 2125.043314 | 2618.54292 | 2371.793117 | 0.301595765 |
| homeostatic | 9dpa | 59.82297196 | 28.76040181 | 44.29168689 | -1.044069025 |
| homeostatic | 9dpa | 26.0408638 | 0 | 13.0204319 | -7.233923517 |
| homeostatic | 9dpa | 79.00952466 | 39.34744808 | 59.17848637 | -0.991834977 |
| homeostatic | 9dpa | 38.69420682 | 106.042239 | 72.36822292 | 1.451052128 |
| homeostatic | 9dpa | 26.02551322 | 0 | 13.01275661 | -7.232686968 |
| homeostatic | 9dpa | 26.02356071 | 0 | 13.01178036 | -7.232347231 |
| homeostatic | 9dpa | 26.02356071 | 0 | 13.01178036 | -7.232347231 |
| homeostatic | 9dpa | 195.6739569 | 139.9026552 | 167.7883061 | -0.481703201 |

| | | | | | |
| --- | --- | --- | --- | --- | --- |
| homeostatic | 9dpa | 40.658695 | 69.22257078 | 54.94063289 | 0.775322464 |
| homeostatic | 9dpa | 365.9589928 | 534.4133096 | 450.1861512 | 0.548320196 |
| homeostatic | 9dpa | 137.0232165 | 56.47395962 | 96.74858805 | -1.285570034 |
| homeostatic | 9dpa | 4364.364894 | 4778.370838 | 4571.367866 | 0.130798113 |
| homeostatic | 9dpa | 25.94264203 | 0 | 12.97132102 | -7.228317263 |
| homeostatic | 9dpa | 130.8119132 | 221.8098507 | 176.310882 | 0.7572721 |
| homeostatic | 9dpa | 214051.3211 | 189002.9453 | 201527.1332 | -0.179555227 |
| homeostatic | 9dpa | 191.0456349 | 160.7345474 | 175.8900912 | -0.26162389 |
| homeostatic | 9dpa | 66.19892508 | 28.27661214 | 47.23776861 | -1.211489399 |
| homeostatic | 9dpa | 8670.70878 | 12393.6311 | 10532.16994 | 0.51539696 |
| homeostatic | 9dpa | 2851.464076 | 4036.990909 | 3444.227493 | 0.501924808 |
| homeostatic | 9dpa | 118.3934689 | 146.7480477 | 132.5707583 | 0.303004337 |
| homeostatic | 9dpa | 557.7865141 | 769.1007975 | 663.4436558 | 0.465258131 |
| homeostatic | 9dpa | 26.55518021 | 47.18699135 | 36.87108578 | 0.843867414 |
| homeostatic | 9dpa | 25.11300732 | 109.2715979 | 67.19230261 | 2.124108325 |
| homeostatic | 9dpa | 37.47657843 | 15.41986787 | 26.44822315 | -1.271732404 |
| homeostatic | 9dpa | 1639.993056 | 2121.424114 | 1880.708585 | 0.371870455 |
| homeostatic | 9dpa | 22.98592479 | 42.59420701 | 32.7900659 | 0.879710099 |
| homeostatic | 9dpa | 53.0357836 | 21.42717633 | 37.23147996 | -1.313223659 |
| homeostatic | 9dpa | 25.80357731 | 0 | 12.90178865 | -7.220161408 |
| homeostatic | 9dpa | 0 | 28.42292703 | 14.21146351 | 7.218773768 |
| homeostatic | 9dpa | 25.78939275 | 0 | 12.89469637 | -7.219235401 |
| homeostatic | 9dpa | 85.63454591 | 119.5737314 | 102.6041386 | 0.483802299 |
| homeostatic | 9dpa | 376.632557 | 437.7478751 | 407.1902161 | 0.216354992 |
| homeostatic | 9dpa | 0 | 28.41077929 | 14.20538964 | 7.217602917 |
| homeostatic | 9dpa | 25.76853347 | 0 | 12.88426673 | -7.218010169 |
| homeostatic | 9dpa | 57.40821927 | 26.10588195 | 41.75705061 | -1.152283979 |
| homeostatic | 9dpa | 818.6249851 | 630.3338812 | 724.4794331 | -0.375589315 |
| homeostatic | 9dpa | 452.5303096 | 517.3384911 | 484.9344004 | 0.197342439 |
| homeostatic | 9dpa | 2664.101798 | 2034.834628 | 2349.468213 | -0.388578826 |
| homeostatic | 9dpa | 25.73328004 | 0 | 12.86664002 | -7.216566876 |
| homeostatic | 9dpa | 1679.757277 | 2260.92429 | 1970.340783 | 0.4290634 |
| homeostatic | 9dpa | 134.4531469 | 100.3194139 | 117.3862804 | -0.424914607 |
| homeostatic | 9dpa | 72.9235104 | 44.895468 | 58.9094892 | -0.700946284 |
| homeostatic | 9dpa | 0 | 28.31334813 | 14.15667406 | 7.21418185 |
| homeostatic | 9dpa | 1497.977957 | 1335.566173 | 1416.772065 | -0.165079969 |
| homeostatic | 9dpa | 0 | 28.325553 | 14.1627765 | 7.213562441 |
| homeostatic | 9dpa | 25.68818024 | 0 | 12.84409012 | -7.214129858 |
| homeostatic | 9dpa | 0 | 28.31747478 | 14.15873739 | 7.212762306 |
| homeostatic | 9dpa | 54.24861412 | 72.1970126 | 63.22281336 | 0.403171569 |
| homeostatic | 9dpa | 75.45432964 | 153.6570557 | 114.5556927 | 1.030150482 |
| homeostatic | 9dpa | 301.3901987 | 267.0975562 | 284.2438774 | -0.179286372 |
| homeostatic | 9dpa | 306.1147341 | 718.9765709 | 512.5456525 | 1.23217176 |
| homeostatic | 9dpa | 11.58345515 | 28.47228022 | 20.02786769 | 1.292309124 |
| homeostatic | 9dpa | 84.65325375 | 54.45241723 | 69.55283549 | -0.6387282 |

| | | | | | |
|---|---|---|---|---|---|
| homeostatic | 9dpa | 632.9614278 | 571.2600096 | 602.1107187 | -0.148765973 |
| homeostatic | 9dpa | 413.7925402 | 292.5460416 | 353.1692909 | -0.496297867 |
| homeostatic | 9dpa | 86.67414824 | 43.93611651 | 65.30513238 | -0.982325734 |
| homeostatic | 9dpa | 101.5544027 | 172.7132775 | 137.1338401 | 0.762990436 |
| homeostatic | 9dpa | 40.20691512 | 22.29177225 | 31.24934369 | -0.861458704 |
| homeostatic | 9dpa | 449.8934812 | 515.5664637 | 482.7299725 | 0.203293726 |
| homeostatic | 9dpa | 104.4606906 | 75.44523204 | 89.95296133 | -0.47120702 |
| homeostatic | 9dpa | 28.8811711 | 51.72962909 | 40.30540009 | 0.839433592 |
| homeostatic | 9dpa | 0 | 28.13086577 | 14.06543288 | 7.203031875 |
| homeostatic | 9dpa | 107.8838083 | 51.06848539 | 79.47614683 | -1.084578908 |
| homeostatic | 9dpa | 51.20848665 | 83.70242875 | 67.4554577 | 0.709658588 |
| homeostatic | 9dpa | 513.9491802 | 422.4810361 | 468.2151081 | -0.279781127 |
| homeostatic | 9dpa | 0 | 28.0486898 | 14.0243449 | 7.200623699 |
| homeostatic | 9dpa | 185.7526103 | 63.91011191 | 124.8313611 | -1.534315047 |
| homeostatic | 9dpa | 25.46268107 | 0 | 12.73134054 | -7.201409322 |
| homeostatic | 9dpa | 25.46268107 | 0 | 12.73134054 | -7.201409322 |
| homeostatic | 9dpa | 85.61956634 | 150.8043395 | 118.2119529 | 0.815033699 |
| homeostatic | 9dpa | 0 | 28.03171745 | 14.01585872 | 7.199273 |
| homeostatic | 9dpa | 336.5507779 | 159.0703738 | 247.8105758 | -1.078943967 |
| homeostatic | 9dpa | 82.10355264 | 44.82942509 | 63.46648887 | -0.878718065 |
| homeostatic | 9dpa | 110.8289661 | 174.8846908 | 142.8568284 | 0.656311477 |
| homeostatic | 9dpa | 0 | 28.01285134 | 14.00642567 | 7.197748039 |
| homeostatic | 9dpa | 0 | 28.01091981 | 14.00545991 | 7.197334829 |
| homeostatic | 9dpa | 39.80607194 | 14.8793743 | 27.34272312 | -1.409638492 |
| homeostatic | 9dpa | 31.3300239 | 45.19325804 | 38.26164097 | 0.525185977 |
| homeostatic | 9dpa | 51.08837497 | 20.16899314 | 35.62868406 | -1.339703697 |
| homeostatic | 9dpa | 842.2918257 | 986.0417774 | 914.1668015 | 0.229075218 |
| homeostatic | 9dpa | 85.12212913 | 38.18816311 | 61.65514612 | -1.161385248 |
| homeostatic | 9dpa | 1920.852992 | 2943.180658 | 2432.016825 | 0.615826381 |
| homeostatic | 9dpa | 63.05076762 | 85.26365418 | 74.1572109 | 0.440253109 |
| homeostatic | 9dpa | 61.79455685 | 105.2241091 | 83.50933298 | 0.774116147 |
| homeostatic | 9dpa | 92.97092755 | 66.28615051 | 79.62853903 | -0.491374626 |
| homeostatic | 9dpa | 432.1288998 | 354.5443959 | 393.3366479 | -0.286314585 |
| homeostatic | 9dpa | 25.28842769 | 0 | 12.64421384 | -7.190728124 |
| homeostatic | 9dpa | 146.0912754 | 115.6799924 | 130.8856339 | -0.345490726 |
| homeostatic | 9dpa | 327.4704147 | 242.0575956 | 284.7640051 | -0.440573686 |
| homeostatic | 9dpa | 403.8860144 | 452.9695692 | 428.4277918 | 0.165598699 |
| homeostatic | 9dpa | 11.95223732 | 159.6018247 | 85.77703099 | 3.739014101 |
| homeostatic | 9dpa | 0 | 27.80544803 | 13.90272401 | 7.187320321 |
| homeostatic | 9dpa | 149.9993299 | 105.5338058 | 127.7665679 | -0.509441868 |
| homeostatic | 9dpa | 223.6610732 | 140.8936629 | 182.2773681 | -0.665905204 |
| homeostatic | 9dpa | 58.26904781 | 5.008997746 | 31.63902278 | -3.509385883 |
| homeostatic | 9dpa | 28.54118121 | 16.04854995 | 22.29486558 | -0.80370962 |
| homeostatic | 9dpa | 32.29850864 | 2.195857406 | 17.24718302 | -3.894917493 |
| homeostatic | 9dpa | 45.76239062 | 19.63603685 | 32.69921374 | -1.225169355 |

| | | | | | |
|---|---|---|---|---|---|
| homeostatic | 9dpa | 123.0646556 | 91.11646204 | 107.0905588 | -0.442134615 |
| homeostatic | 9dpa | 44.21283139 | 140.4979899 | 92.35541067 | 1.667966987 |
| homeostatic | 9dpa | 0 | 27.69663511 | 13.84831756 | 7.181425775 |
| homeostatic | 9dpa | 295.8678326 | 233.9612936 | 264.9145631 | -0.337452095 |
| homeostatic | 9dpa | 154.3249498 | 112.0203971 | 133.1726734 | -0.469114389 |
| homeostatic | 9dpa | 575.8636284 | 512.1542254 | 544.0089269 | -0.164347273 |
| homeostatic | 9dpa | 40.43037101 | 55.2240702 | 47.8272206 | 0.45699785 |
| homeostatic | 9dpa | 466.678077 | 381.8212919 | 424.2496845 | -0.294334333 |
| homeostatic | 9dpa | 193.3300891 | 90.52703 | 141.9285596 | -1.086371636 |
| homeostatic | 9dpa | 55.77615063 | 14.469952 | 35.12305132 | -1.939957893 |
| homeostatic | 9dpa | 114.7277589 | 238.5587209 | 176.6432399 | 1.058779822 |
| homeostatic | 9dpa | 32.83390121 | 15.87738088 | 24.35564104 | -1.048795219 |
| homeostatic | 9dpa | 0 | 27.56118467 | 13.78059233 | 7.173614333 |
| homeostatic | 9dpa | 0 | 27.54738999 | 13.773695 | 7.173375361 |
| homeostatic | 9dpa | 88.49984068 | 129.1063546 | 108.8030976 | 0.543465945 |
| homeostatic | 9dpa | 24.97735065 | 0 | 12.48867532 | -7.173653039 |
| homeostatic | 9dpa | 47.63215134 | 77.02380156 | 62.32797645 | 0.697699558 |
| homeostatic | 9dpa | 95.66329779 | 67.60470241 | 81.6340001 | -0.492263392 |
| homeostatic | 9dpa | 0 | 27.46363508 | 13.73181754 | 7.170056521 |
| homeostatic | 9dpa | 516.560888 | 595.8188677 | 556.1898778 | 0.207932612 |
| homeostatic | 9dpa | 50.25075208 | 76.4197581 | 63.33525509 | 0.612510308 |
| homeostatic | 9dpa | 0 | 27.39972339 | 13.6998617 | 7.165516493 |
| homeostatic | 9dpa | 10234.08929 | 8434.700958 | 9334.395125 | -0.27906712 |
| homeostatic | 9dpa | 24.84007471 | 0 | 12.42003736 | -7.165415573 |
| homeostatic | 9dpa | 24.84007471 | 0 | 12.42003736 | -7.165415573 |
| homeostatic | 9dpa | 2.218674616 | 26.19891374 | 14.20879418 | 3.576289922 |
| homeostatic | 9dpa | 219.0453472 | 180.3525488 | 199.698948 | -0.285231802 |
| homeostatic | 9dpa | 1678.595113 | 1840.571729 | 1759.583421 | 0.133105902 |
| homeostatic | 9dpa | 0 | 27.29557281 | 13.6477864 | 7.161288468 |
| homeostatic | 9dpa | 241.1547031 | 131.315493 | 186.2350981 | -0.877428741 |
| homeostatic | 9dpa | 147.1276898 | 19.69583449 | 83.41176213 | -2.893564535 |
| homeostatic | 9dpa | 24.75185147 | 0 | 12.37592574 | -7.160568767 |
| homeostatic | 9dpa | 268.7089472 | 134.4007766 | 201.5548619 | -1.001981885 |
| homeostatic | 9dpa | 24.75006776 | 0 | 12.37503388 | -7.159873699 |
| homeostatic | 9dpa | 44.16625632 | 25.12656679 | 34.64641155 | -0.796538233 |
| homeostatic | 9dpa | 306.6722613 | 376.7869498 | 341.7296056 | 0.292807782 |
| homeostatic | 9dpa | 74.8483688 | 32.89732873 | 53.87284877 | -1.177352571 |
| homeostatic | 9dpa | 24.71968898 | 0 | 12.35984449 | -7.157905911 |
| homeostatic | 9dpa | 1879.443634 | 2258.410424 | 2068.927029 | 0.265688954 |
| homeostatic | 9dpa | 90.70097494 | 158.0580872 | 124.3795311 | 0.800961968 |
| homeostatic | 9dpa | 435.7728689 | 948.4877791 | 692.130324 | 1.12214107 |
| homeostatic | 9dpa | 69.82577933 | 105.9310685 | 87.87842392 | 0.599087216 |
| homeostatic | 9dpa | 0 | 27.19016623 | 13.59508311 | 7.155309503 |
| homeostatic | 9dpa | 588.3204208 | 499.1570868 | 543.7387538 | -0.239909181 |
| homeostatic | 9dpa | 35.24634627 | 22.54344105 | 28.89489366 | -0.674831621 |

| | | | | | |
|---|---|---|---|---|---|
| homeostatic | 9dpa | 5005.2134 | 6766.245127 | 5885.729263 | 0.435033338 |
| homeostatic | 9dpa | 549.9862682 | 485.1491837 | 517.567726 | -0.180888644 |
| homeostatic | 9dpa | 69.45432617 | 30.39502285 | 49.92467451 | -1.190756994 |
| homeostatic | 9dpa | 24.64417384 | 0 | 12.32208692 | -7.154194391 |
| homeostatic | 9dpa | 116.095431 | 59.88844603 | 87.99193849 | -0.965885949 |
| homeostatic | 9dpa | 21.44628033 | 45.56499335 | 33.50563684 | 1.080292896 |
| homeostatic | 9dpa | 0 | 27.08994501 | 13.54497251 | 7.148883532 |
| homeostatic | 9dpa | 1729.688066 | 2192.660039 | 1961.174053 | 0.343041163 |
| homeostatic | 9dpa | 7.792460565 | 50.59247571 | 29.19246814 | 2.701764403 |
| homeostatic | 9dpa | 0 | 27.03815582 | 13.51907791 | 7.146133233 |
| homeostatic | 9dpa | 63.2545664 | 25.91076072 | 44.58266356 | -1.295019766 |
| homeostatic | 9dpa | 1501.972069 | 1233.562915 | 1367.767492 | -0.284316711 |
| homeostatic | 9dpa | 24.06248349 | 40.63634523 | 32.34941436 | 0.763662197 |
| homeostatic | 9dpa | 43.42295802 | 68.15572745 | 55.78934273 | 0.638351658 |
| homeostatic | 9dpa | 0 | 26.95326933 | 13.47663466 | 7.141563897 |
| homeostatic | 9dpa | 1024.072107 | 1265.968483 | 1145.020295 | 0.304934317 |
| homeostatic | 9dpa | 239.869104 | 197.507309 | 218.6882065 | -0.275252813 |
| homeostatic | 9dpa | 24.43228204 | 0 | 12.21614102 | -7.14124059 |
| homeostatic | 9dpa | 55.54860181 | 131.3773554 | 93.46297859 | 1.243744303 |
| homeostatic | 9dpa | 808.9338762 | 896.4573082 | 852.6955922 | 0.147094236 |
| homeostatic | 9dpa | 24.41477896 | 0 | 12.20738948 | -7.140211083 |
| homeostatic | 9dpa | 0 | 26.87589288 | 13.43794644 | 7.138861995 |
| homeostatic | 9dpa | 30.17555948 | 45.73855046 | 37.95705497 | 0.594232585 |
| homeostatic | 9dpa | 105.4073251 | 74.28971231 | 89.8485187 | -0.490631296 |
| homeostatic | 9dpa | 137.706217 | 253.7533705 | 195.7297938 | 0.882354756 |
| homeostatic | 9dpa | 1932.534402 | 1305.738447 | 1619.136425 | -0.56588237 |
| homeostatic | 9dpa | 24.2199716 | 38.96544655 | 31.59270907 | 0.686164674 |
| homeostatic | 9dpa | 7202.921083 | 7626.753797 | 7414.83744 | 0.083120172 |
| homeostatic | 9dpa | 312.4210356 | 356.9457358 | 334.6833857 | 0.192506688 |
| homeostatic | 9dpa | 0 | 26.81955524 | 13.40977762 | 7.135777248 |
| homeostatic | 9dpa | 46.76663502 | 28.19069512 | 37.47866507 | -0.736381221 |
| homeostatic | 9dpa | 24.30967211 | 0 | 12.15483606 | -7.134347595 |
| homeostatic | 9dpa | 0 | 26.78638464 | 13.39319232 | 7.132577169 |
| homeostatic | 9dpa | 1123.238447 | 1244.550225 | 1183.894336 | 0.149878019 |
| homeostatic | 9dpa | 76.52577314 | 52.39627923 | 64.46102618 | -0.554082877 |
| homeostatic | 9dpa | 73.89798617 | 153.3416745 | 113.6198303 | 1.053724964 |
| homeostatic | 9dpa | 179.4070072 | 111.3218019 | 145.3644046 | -0.694066523 |
| homeostatic | 9dpa | 0 | 26.70187113 | 13.35093556 | 7.127859409 |
| homeostatic | 9dpa | 2620.152305 | 3160.430653 | 2890.291479 | 0.270913536 |
| homeostatic | 9dpa | 43.55328849 | 66.08169892 | 54.8174937 | 0.609742624 |
| homeostatic | 9dpa | 99.48800618 | 168.5476151 | 134.0178106 | 0.76335124 |
| homeostatic | 9dpa | 1040.950661 | 1320.397848 | 1180.674254 | 0.343195882 |
| homeostatic | 9dpa | 76.47928014 | 137.781335 | 107.1303076 | 0.844599354 |
| homeostatic | 9dpa | 209.5267054 | 168.7584799 | 189.1425927 | -0.322939515 |
| homeostatic | 9dpa | 106.584719 | 66.09057976 | 86.33764937 | -0.700621521 |

| | | | | | |
|---|---|---|---|---|---|
| homeostatic | 9dpa | 126.845663 | 88.03205119 | 107.4388571 | -0.520824633 |
| homeostatic | 9dpa | 2228.739534 | 1873.840152 | 2051.289843 | -0.250704072 |
| homeostatic | 9dpa | 1017.360422 | 1230.814989 | 1124.087706 | 0.274634567 |
| homeostatic | 9dpa | 24.15974406 | 0 | 12.07987203 | -7.124842667 |
| homeostatic | 9dpa | 44.29195464 | 22.02586233 | 33.15890848 | -1.011303083 |
| homeostatic | 9dpa | 580.1318823 | 732.5972906 | 656.3645864 | 0.338597181 |
| homeostatic | 9dpa | 239.1014202 | 273.6557377 | 256.378579 | 0.199810803 |
| homeostatic | 9dpa | 0 | 26.60226039 | 13.3011302 | 7.122995737 |
| homeostatic | 9dpa | 0 | 26.59773779 | 13.2988689 | 7.122216472 |
| homeostatic | 9dpa | 682.5020704 | 589.2809552 | 635.8915128 | -0.214787835 |
| homeostatic | 9dpa | 439.8842061 | 508.2443992 | 474.0643026 | 0.210165481 |
| homeostatic | 9dpa | 571.7053886 | 806.3829445 | 689.0441666 | 0.497057169 |
| homeostatic | 9dpa | 441.3997066 | 597.4098631 | 519.4047848 | 0.43792167 |
| homeostatic | 9dpa | 295.5607435 | 233.1245878 | 264.3426657 | -0.339602458 |
| homeostatic | 9dpa | 206.6667944 | 323.5211841 | 265.0939893 | 0.649408079 |
| homeostatic | 9dpa | 0 | 26.47874859 | 13.2393743 | 7.115961939 |
| homeostatic | 9dpa | 0 | 26.45778103 | 13.22889052 | 7.114441215 |
| homeostatic | 9dpa | 836.0480311 | 1131.819629 | 983.93383 | 0.438563127 |
| homeostatic | 9dpa | 200.0797854 | 127.4709389 | 163.7753621 | -0.645122915 |
| homeostatic | 9dpa | 450.5946878 | 575.1837443 | 512.889216 | 0.355063138 |
| homeostatic | 9dpa | 0 | 26.38540084 | 13.19270042 | 7.111073713 |
| homeostatic | 9dpa | 237.7018567 | 183.9271894 | 210.814523 | -0.369504608 |
| homeostatic | 9dpa | 180.2186756 | 122.7999891 | 151.5093323 | -0.558271331 |
| homeostatic | 9dpa | 101.2895391 | 76.09684992 | 88.69319451 | -0.418000593 |
| homeostatic | 9dpa | 104.7397065 | 214.9158625 | 159.8277845 | 1.033807285 |
| homeostatic | 9dpa | 0 | 26.32804042 | 13.16402021 | 7.108304068 |
| homeostatic | 9dpa | 55.00787733 | 22.39063974 | 38.69925854 | -1.294880279 |
| homeostatic | 9dpa | 22.91260024 | 44.79426153 | 33.85343088 | 0.97207497 |
| homeostatic | 9dpa | 32.05192122 | 60.99000097 | 46.5209611 | 0.929969496 |
| homeostatic | 9dpa | 0 | 26.28486682 | 13.14243341 | 7.107087317 |
| homeostatic | 9dpa | 56.23115542 | 138.5386568 | 97.38490612 | 1.300437669 |
| homeostatic | 9dpa | 56.57575508 | 6.966695719 | 31.7712254 | -3.037866046 |
| homeostatic | 9dpa | 0 | 26.26889105 | 13.13444553 | 7.106115183 |
| homeostatic | 9dpa | 3165.065859 | 2714.482908 | 2939.774383 | -0.221303515 |
| homeostatic | 9dpa | 23.85608137 | 0 | 11.92804069 | -7.106973455 |
| homeostatic | 9dpa | 650.9163653 | 508.0338238 | 579.4750946 | -0.357445572 |
| homeostatic | 9dpa | 47.64211097 | 80.96985263 | 64.3059818 | 0.757638409 |
| homeostatic | 9dpa | 9956.527839 | 11395.31503 | 10675.92144 | 0.194668025 |
| homeostatic | 9dpa | 436.828649 | 356.155413 | 396.492031 | -0.298380865 |
| homeostatic | 9dpa | 268.8484278 | 421.861602 | 345.3550149 | 0.649298446 |
| homeostatic | 9dpa | 23.80683861 | 0 | 11.9034193 | -7.104197541 |
| homeostatic | 9dpa | 243.8605036 | 110.5406082 | 177.2005559 | -1.141414965 |
| homeostatic | 9dpa | 23.76836697 | 0 | 11.88418349 | -7.101524166 |
| homeostatic | 9dpa | 23.757644 | 0 | 11.878822 | -7.10141694 |
| homeostatic | 9dpa | 49.42434469 | 73.55127437 | 61.48780953 | 0.571845471 |

| | | | | | |
|---|---|---|---|---|---|
| homeostatic | 9dpa | 569.4917415 | 642.6181912 | 606.0549664 | 0.176074404 |
| homeostatic | 9dpa | 1038.972448 | 1145.661242 | 1092.316845 | 0.136958614 |
| homeostatic | 9dpa | 15.45681057 | 30.55091932 | 23.00386494 | 0.984296208 |
| homeostatic | 9dpa | 0 | 26.10440388 | 13.05220194 | 7.095909981 |
| homeostatic | 9dpa | 49.70677343 | 78.49297297 | 64.0998732 | 0.645308107 |
| homeostatic | 9dpa | 232.6781024 | 165.5561948 | 199.1171486 | -0.495344061 |
| homeostatic | 9dpa | 126.0269807 | 73.4900582 | 99.75851943 | -0.782339284 |
| homeostatic | 9dpa | 23.67397786 | 0 | 11.83698893 | -7.095734691 |
| homeostatic | 9dpa | 497.7125946 | 422.2439197 | 459.9782572 | -0.239774258 |
| homeostatic | 9dpa | 66.34322775 | 107.4235175 | 86.88337262 | 0.693145639 |
| homeostatic | 9dpa | 105.7805199 | 142.9455296 | 124.3630247 | 0.438309344 |
| homeostatic | 9dpa | 568.5780567 | 947.8300152 | 758.204036 | 0.736961958 |
| homeostatic | 9dpa | 15.02127442 | 28.98928209 | 22.00527825 | 0.955246172 |
| homeostatic | 9dpa | 37.15844166 | 21.01077959 | 29.08461062 | -0.801105209 |
| homeostatic | 9dpa | 218.8956791 | 256.8283465 | 237.8620128 | 0.228743425 |
| homeostatic | 9dpa | 42.78162467 | 116.5470657 | 79.66434518 | 1.445982321 |
| homeostatic | 9dpa | 0 | 25.962729 | 12.9813645 | 7.087867048 |
| homeostatic | 9dpa | 0 | 25.96711795 | 12.98355897 | 7.08780401 |
| homeostatic | 9dpa | 159.1168258 | 196.8486806 | 177.9827532 | 0.314036998 |
| homeostatic | 9dpa | 197.8841376 | 228.2407749 | 213.0624562 | 0.202204974 |
| homeostatic | 9dpa | 85.26444994 | 56.92502339 | 71.09473666 | -0.584667719 |
| homeostatic | 9dpa | 1883.60539 | 1675.995703 | 1779.800547 | -0.168671514 |
| homeostatic | 9dpa | 640.4059618 | 719.4266119 | 679.9162868 | 0.162855701 |
| homeostatic | 9dpa | 40.30407083 | 80.73572227 | 60.51989655 | 0.99398702 |
| homeostatic | 9dpa | 85.25973776 | 28.33131403 | 56.7955259 | -1.585640711 |
| homeostatic | 9dpa | 892.0464809 | 1026.717377 | 959.3819291 | 0.203309508 |
| homeostatic | 9dpa | 2603.404422 | 3173.377124 | 2888.390773 | 0.286004967 |
| homeostatic | 9dpa | 320.0082412 | 405.471461 | 362.7398511 | 0.339153839 |
| homeostatic | 9dpa | 42.82115948 | 15.35943196 | 29.09029572 | -1.487620102 |
| homeostatic | 9dpa | 31.01902724 | 123.5088398 | 77.26393352 | 1.993387875 |
| homeostatic | 9dpa | 35.24104898 | 22.09837961 | 28.6697143 | -0.691652337 |
| homeostatic | 9dpa | 188.7978478 | 144.2902621 | 166.5440549 | -0.389416289 |
| homeostatic | 9dpa | 23.41414661 | 0 | 11.70707331 | -7.079808079 |
| homeostatic | 9dpa | 0 | 25.77689771 | 12.88844886 | 7.078603328 |
| homeostatic | 9dpa | 0 | 25.77689771 | 12.88844886 | 7.078603328 |
| homeostatic | 9dpa | 45.42542141 | 29.67807389 | 37.55174765 | -0.634579827 |
| homeostatic | 9dpa | 96.19913138 | 61.62644399 | 78.91278768 | -0.650207014 |
| homeostatic | 9dpa | 23.38750029 | 0 | 11.69375014 | -7.078736365 |
| homeostatic | 9dpa | 4143.020398 | 4625.22133 | 4384.120864 | 0.159336191 |
| homeostatic | 9dpa | 284.221054 | 218.379094 | 251.300074 | -0.384415429 |
| homeostatic | 9dpa | 14.96696245 | 34.87865378 | 24.92280811 | 1.230332144 |
| homeostatic | 9dpa | 299.9291938 | 391.7919451 | 345.8605694 | 0.386077627 |
| homeostatic | 9dpa | 0 | 25.70040848 | 12.85020424 | 7.074373233 |
| homeostatic | 9dpa | 422.1230742 | 287.080936 | 354.6020051 | -0.557363567 |
| homeostatic | 9dpa | 57.96640344 | 27.98984711 | 42.97812527 | -1.051630405 |

| | | | | | |
|---|---|---|---|---|---|
| homeostatic | 9dpa | 15.82750757 | 67.37644695 | 41.60197726 | 2.089916075 |
| homeostatic | 9dpa | 23.32422357 | 0 | 11.66211178 | -7.074053428 |
| homeostatic | 9dpa | 23.32422357 | 0 | 11.66211178 | -7.074053428 |
| homeostatic | 9dpa | 252.8597861 | 170.6886412 | 211.7742137 | -0.563329483 |
| homeostatic | 9dpa | 201.033891 | 167.9523502 | 184.4931206 | -0.255182575 |
| homeostatic | 9dpa | 94.22019019 | 33.57221608 | 63.89620313 | -1.481663068 |
| homeostatic | 9dpa | 182.6998245 | 44.05936108 | 113.3795928 | -2.04867753 |
| homeostatic | 9dpa | 23.2854694 | 0 | 11.6427347 | -7.071893051 |
| homeostatic | 9dpa | 4.058985148 | 45.52428246 | 24.79163381 | 3.470114475 |
| homeostatic | 9dpa | 53.18409554 | 75.01490313 | 64.09949934 | 0.490149955 |
| homeostatic | 9dpa | 291.3496229 | 257.0062248 | 274.1779238 | -0.182659792 |
| homeostatic | 9dpa | 141.9878762 | 100.8953929 | 121.4416346 | -0.497974428 |
| homeostatic | 9dpa | 239.1686727 | 270.4643095 | 254.8164911 | 0.179335595 |
| homeostatic | 9dpa | 23.22350701 | 0 | 11.61175351 | -7.068364741 |
| homeostatic | 9dpa | 0 | 25.58125565 | 12.79062782 | 7.067071728 |
| homeostatic | 9dpa | 805.1564035 | 581.6777497 | 693.4170766 | -0.46904686 |
| homeostatic | 9dpa | 210.4588148 | 168.0042206 | 189.2315177 | -0.328989696 |
| homeostatic | 9dpa | 186.7619884 | 158.2272412 | 172.4946148 | -0.24074538 |
| homeostatic | 9dpa | 23.21792625 | 0 | 11.60896312 | -7.067721733 |
| homeostatic | 9dpa | 23.21792625 | 0 | 11.60896312 | -7.067721733 |
| homeostatic | 9dpa | 425.2094768 | 366.0748639 | 395.6421703 | -0.214086611 |
| homeostatic | 9dpa | 36.88438234 | 23.38156297 | 30.13297266 | -0.64635213 |
| homeostatic | 9dpa | 908.3479279 | 1212.274683 | 1060.311306 | 0.415548612 |
| homeostatic | 9dpa | 218.4096919 | 101.2305607 | 159.8201263 | -1.109705797 |
| homeostatic | 9dpa | 122.0074408 | 151.5335178 | 136.7704793 | 0.313235612 |
| homeostatic | 9dpa | 51.0976101 | 14.62861901 | 32.86311456 | -1.795872962 |
| homeostatic | 9dpa | 54.1114701 | 37.24541943 | 45.67844477 | -0.557611686 |
| homeostatic | 9dpa | 107.942233 | 147.8796374 | 127.9109352 | 0.453846836 |
| homeostatic | 9dpa | 0 | 25.4713814 | 12.7356907 | 7.061428295 |
| homeostatic | 9dpa | 0 | 25.46247497 | 12.73123748 | 7.06117026 |
| homeostatic | 9dpa | 1303.806779 | 1437.834716 | 1370.820748 | 0.140945104 |
| homeostatic | 9dpa | 74.11652433 | 36.45570536 | 55.28611484 | -1.036684924 |
| homeostatic | 9dpa | 2191.875221 | 1811.452845 | 2001.664033 | -0.275175576 |
| homeostatic | 9dpa | 62.99126539 | 96.42217675 | 79.70672107 | 0.612349554 |
| homeostatic | 9dpa | 2503.818181 | 1836.698821 | 2170.258501 | -0.446392364 |
| homeostatic | 9dpa | 284.1431818 | 244.9454958 | 264.5443388 | -0.215121385 |
| homeostatic | 9dpa | 118.157464 | 67.51877886 | 92.83812145 | -0.812998863 |
| homeostatic | 9dpa | 176.3887014 | 240.2897564 | 208.3392289 | 0.445956297 |
| homeostatic | 9dpa | 23.03602896 | 0 | 11.51801448 | -7.056958074 |
| homeostatic | 9dpa | 2913.113422 | 3491.114414 | 3202.113918 | 0.261876748 |
| homeostatic | 9dpa | 33.40436146 | 58.99628901 | 46.20032524 | 0.823842978 |
| homeostatic | 9dpa | 204.6030857 | 121.1623809 | 162.8827333 | -0.755683641 |
| homeostatic | 9dpa | 189.4526505 | 128.6206853 | 159.0366679 | -0.559867129 |
| homeostatic | 9dpa | 0 | 25.35153259 | 12.67576629 | 7.053515001 |
| homeostatic | 9dpa | 266.7970506 | 207.6344084 | 237.2157295 | -0.364547907 |

| | | | | | |
|---|---|---|---|---|---|
| homeostatic | 9dpa | 22.98219015 | 0 | 11.49109507 | -7.053533766 |
| homeostatic | 9dpa | 125.0423507 | 163.3821792 | 144.2122649 | 0.388244757 |
| homeostatic | 9dpa | 230.5771678 | 300.7607582 | 265.668963 | 0.386770969 |
| homeostatic | 9dpa | 257.6836949 | 214.8496938 | 236.2666944 | -0.254946641 |
| homeostatic | 9dpa | 94.69296828 | 117.7052902 | 106.1991292 | 0.313949368 |
| homeostatic | 9dpa | 1511.086468 | 1684.450454 | 1597.768461 | 0.156549375 |
| homeostatic | 9dpa | 22.91820743 | 0 | 11.45910371 | -7.049657586 |
| homeostatic | 9dpa | 69.48401009 | 107.8739572 | 88.67898362 | 0.640671311 |
| homeostatic | 9dpa | 9831.127035 | 11742.42474 | 10786.77589 | 0.256334014 |
| homeostatic | 9dpa | 12.40245462 | 155.5013058 | 83.95188022 | 3.642770972 |
| homeostatic | 9dpa | 38.23361497 | 25.44476991 | 31.83919244 | -0.575378877 |
| homeostatic | 9dpa | 15.71913724 | 56.9399998 | 36.32956852 | 1.858383208 |
| homeostatic | 9dpa | 143.9369913 | 60.23615381 | 102.0865726 | -1.263770844 |
| homeostatic | 9dpa | 0 | 25.21484045 | 12.60742022 | 7.045274005 |
| homeostatic | 9dpa | 22.87610166 | 0 | 11.43805083 | -7.046263779 |
| homeostatic | 9dpa | 857.7085492 | 537.4887244 | 697.5986368 | -0.675017216 |
| homeostatic | 9dpa | 22.8382884 | 0 | 11.4191442 | -7.043888644 |
| homeostatic | 9dpa | 70.27082491 | 101.5721394 | 85.92148217 | 0.533132072 |
| homeostatic | 9dpa | 225.0531508 | 170.4591325 | 197.7561416 | -0.408662338 |
| homeostatic | 9dpa | 715.4755053 | 622.1810207 | 668.828263 | -0.203770358 |
| homeostatic | 9dpa | 602.8016031 | 505.0374531 | 553.9195281 | -0.260207616 |
| homeostatic | 9dpa | 0 | 25.05926693 | 12.52963346 | 7.038161739 |
| homeostatic | 9dpa | 156.5566003 | 126.6553804 | 141.6059904 | -0.299617528 |
| homeostatic | 9dpa | 22.73443518 | 0 | 11.36721759 | -7.037726395 |
| homeostatic | 9dpa | 22.71979413 | 0 | 11.35989707 | -7.036731416 |
| homeostatic | 9dpa | 115.6389924 | 260.238171 | 187.9385817 | 1.170479003 |
| homeostatic | 9dpa | 0 | 24.97048163 | 12.48524081 | 7.032770895 |
| homeostatic | 9dpa | 0 | 24.97048163 | 12.48524081 | 7.032770895 |
| homeostatic | 9dpa | 0 | 24.97048163 | 12.48524081 | 7.032770895 |
| homeostatic | 9dpa | 0 | 24.97048163 | 12.48524081 | 7.032770895 |
| homeostatic | 9dpa | 1145.548617 | 1482.35043 | 1313.949524 | 0.372195889 |
| homeostatic | 9dpa | 780.1081284 | 658.899813 | 719.5039707 | -0.24351482 |
| homeostatic | 9dpa | 22.65828823 | 0 | 11.32914412 | -7.033048518 |
| homeostatic | 9dpa | 75.18462694 | 165.7564572 | 120.4705421 | 1.135715985 |
| homeostatic | 9dpa | 241.449183 | 169.1004243 | 205.2748037 | -0.517816704 |
| homeostatic | 9dpa | 64.77221786 | 43.05439819 | 53.91330803 | -0.596655692 |
| homeostatic | 9dpa | 3562.387514 | 1725.466587 | 2643.92705 | -1.046149942 |
| homeostatic | 9dpa | 110.2610906 | 228.4207838 | 169.3409372 | 1.050684333 |
| homeostatic | 9dpa | 651.7036025 | 794.7598624 | 723.2317324 | 0.287293997 |
| homeostatic | 9dpa | 50.71642916 | 27.27920124 | 38.9978152 | -0.906384373 |
| homeostatic | 9dpa | 22.57567243 | 0 | 11.28783621 | -7.027594138 |
| homeostatic | 9dpa | 122.4814391 | 171.0261276 | 146.7537834 | 0.485018041 |
| homeostatic | 9dpa | 39.6743283 | 106.5084786 | 73.09140344 | 1.42291635 |
| homeostatic | 9dpa | 61.35212121 | 92.12271671 | 76.73741896 | 0.585892012 |
| homeostatic | 9dpa | 22.52383728 | 0 | 11.26191864 | -7.024292871 |

| | | | | | |
|---|---|---|---|---|---|
| homeostatic | 9dpa | 0 | 24.80351504 | 12.40175752 | 7.023090344 |
| homeostatic | 9dpa | 63.50558138 | 27.45634933 | 45.48096536 | -1.214244774 |
| homeostatic | 9dpa | 22.51636647 | 0 | 11.25818324 | -7.024059418 |
| homeostatic | 9dpa | 89.42134019 | 39.21643242 | 64.3188863 | -1.202026568 |
| homeostatic | 9dpa | 141.707847 | 107.9297825 | 124.8188148 | -0.400210646 |
| homeostatic | 9dpa | 22.48671582 | 0 | 11.24335791 | -7.022300072 |
| homeostatic | 9dpa | 65.15123308 | 90.19764305 | 77.67443806 | 0.466509212 |
| homeostatic | 9dpa | 0 | 24.7859107 | 12.39295535 | 7.020566595 |
| homeostatic | 9dpa | 60.70494029 | 154.5023707 | 107.6036555 | 1.346709855 |
| homeostatic | 9dpa | 297.3684707 | 369.316207 | 333.3423388 | 0.307620112 |
| homeostatic | 9dpa | 438.6199139 | 358.7241474 | 398.6720306 | -0.287997029 |
| homeostatic | 9dpa | 72.45098156 | 38.52542062 | 55.48820109 | -0.924426506 |
| homeostatic | 9dpa | 22.45384356 | 0 | 11.22692178 | -7.019751967 |
| homeostatic | 9dpa | 99.28188393 | 132.7885976 | 116.0352408 | 0.417168456 |
| homeostatic | 9dpa | 176.8686792 | 109.1598491 | 143.0142641 | -0.701484952 |
| homeostatic | 9dpa | 304.550472 | 385.295586 | 344.923029 | 0.33980529 |
| homeostatic | 9dpa | 4110.955096 | 2597.313093 | 3354.134094 | -0.662486725 |
| homeostatic | 9dpa | 644.4247308 | 526.5179343 | 585.4713325 | -0.294163848 |
| homeostatic | 9dpa | 11739.07891 | 15696.36664 | 13717.72277 | 0.41923004 |
| homeostatic | 9dpa | 623.3516219 | 713.3389001 | 668.345261 | 0.194377992 |
| homeostatic | 9dpa | 108.5480159 | 83.59485312 | 96.07143452 | -0.387701109 |
| homeostatic | 9dpa | 0 | 24.64486285 | 12.32243142 | 7.014196563 |
| homeostatic | 9dpa | 7670.169149 | 5915.738607 | 6792.953878 | -0.374386118 |
| homeostatic | 9dpa | 37.00995068 | 83.9868803 | 60.49841549 | 1.179712915 |
| homeostatic | 9dpa | 32.51555019 | 14.97985099 | 23.74770059 | -1.086304399 |
| homeostatic | 9dpa | 400.4079302 | 338.9688305 | 369.6883804 | -0.240113662 |
| homeostatic | 9dpa | 258.6655053 | 194.9217761 | 226.7936407 | -0.407235633 |
| homeostatic | 9dpa | 128.6492168 | 43.39474155 | 86.02197918 | -1.565843347 |
| homeostatic | 9dpa | 22.32736 | 0 | 11.16368 | -7.011853682 |
| homeostatic | 9dpa | 130.4735951 | 108.9989859 | 119.7362905 | -0.262791861 |
| homeostatic | 9dpa | 147.4819992 | 182.0014887 | 164.741744 | 0.303040179 |
| homeostatic | 9dpa | 0 | 24.60170455 | 12.30085228 | 7.010246161 |
| homeostatic | 9dpa | 32.03870801 | 86.46910018 | 59.25390409 | 1.431694206 |
| homeostatic | 9dpa | 83.84960623 | 62.07772038 | 72.9636633 | -0.424528293 |
| homeostatic | 9dpa | 154.2617696 | 122.8410622 | 138.5514159 | -0.326044422 |
| homeostatic | 9dpa | 174.6328994 | 110.4107161 | 142.5218078 | -0.662804148 |
| homeostatic | 9dpa | 123.8051359 | 54.6282127 | 89.21667429 | -1.179092018 |
| homeostatic | 9dpa | 88.91148084 | 128.1968503 | 108.5541656 | 0.525688717 |
| homeostatic | 9dpa | 0 | 24.52492407 | 12.26246204 | 7.006866076 |
| homeostatic | 9dpa | 362.3965851 | 305.8283108 | 334.1124479 | -0.249071427 |
| homeostatic | 9dpa | 1197.122292 | 1073.05584 | 1135.089066 | -0.159126406 |
| homeostatic | 9dpa | 0 | 24.51033952 | 12.25516976 | 7.004263697 |
| homeostatic | 9dpa | 2981.246877 | 2470.275844 | 2725.761361 | -0.271708183 |
| homeostatic | 9dpa | 1515.25845 | 1214.275035 | 1364.766742 | -0.320373464 |
| homeostatic | 9dpa | 292.944156 | 418.4956279 | 355.719892 | 0.513096211 |

| | | | | | |
|---|---|---|---|---|---|
| homeostatic | 9dpa | 96.96296067 | 159.9951126 | 128.4790367 | 0.723154571 |
| homeostatic | 9dpa | 88.9789524 | 117.6834887 | 103.3312205 | 0.405332829 |
| homeostatic | 9dpa | 756.2054399 | 525.2879585 | 640.7466992 | -0.526412918 |
| homeostatic | 9dpa | 201.6984414 | 153.7457653 | 177.7221034 | -0.388898045 |
| homeostatic | 9dpa | 43.60244588 | 12.67557193 | 28.13900891 | -1.774671444 |
| homeostatic | 9dpa | 0 | 24.41170356 | 12.20585178 | 6.999849805 |
| homeostatic | 9dpa | 122.8331431 | 91.76117479 | 107.2971589 | -0.423708516 |
| homeostatic | 9dpa | 259.5230146 | 215.2221149 | 237.3725648 | -0.269595134 |
| homeostatic | 9dpa | 19.60016456 | 54.70255716 | 37.15136086 | 1.487890456 |
| homeostatic | 9dpa | 128.2726242 | 81.95980604 | 105.1162151 | -0.648851093 |
| homeostatic | 9dpa | 22.09970019 | 0 | 11.0498501 | -6.997101364 |
| homeostatic | 9dpa | 139.6724794 | 180.8318192 | 160.2521493 | 0.373334424 |
| homeostatic | 9dpa | 232.4734359 | 308.646024 | 270.55973 | 0.407130002 |
| homeostatic | 9dpa | 53.37148403 | 82.42712539 | 67.89930471 | 0.62619043 |
| homeostatic | 9dpa | 161.2138293 | 122.3690028 | 141.7914161 | -0.407049604 |
| homeostatic | 9dpa | 111.3315876 | 140.4030215 | 125.8673045 | 0.333326066 |
| homeostatic | 9dpa | 99.52208238 | 77.73993857 | 88.63101048 | -0.357475221 |
| homeostatic | 9dpa | 81.45026977 | 54.11285216 | 67.78156097 | -0.5753292 |
| homeostatic | 9dpa | 326.3539351 | 267.2322855 | 296.7931103 | -0.293023389 |
| homeostatic | 9dpa | 611.1193856 | 725.2828648 | 668.2011252 | 0.248327333 |
| homeostatic | 9dpa | 75.68436381 | 56.6441061 | 66.16423496 | -0.421210592 |
| homeostatic | 9dpa | 0 | 24.3134278 | 12.1567139 | 6.992768872 |
| homeostatic | 9dpa | 454.4793126 | 350.7249647 | 402.6021387 | -0.378188673 |
| homeostatic | 9dpa | 20.57170478 | 33.68762406 | 27.12966442 | 0.69943336 |
| homeostatic | 9dpa | 66.96475934 | 40.22600942 | 53.59538438 | -0.725445046 |
| homeostatic | 9dpa | 0 | 24.27111506 | 12.13555753 | 6.991878076 |
| homeostatic | 9dpa | 707.8088682 | 855.9516447 | 781.8802564 | 0.275569803 |
| homeostatic | 9dpa | 16920.63302 | 22782.72238 | 19851.6777 | 0.429116676 |
| homeostatic | 9dpa | 605.0143918 | 468.0290453 | 536.5217185 | -0.368678333 |
| homeostatic | 9dpa | 2418.743246 | 1328.713422 | 1873.728334 | -0.864233391 |
| homeostatic | 9dpa | 147.2270083 | 192.1106973 | 169.6688528 | 0.387203027 |
| homeostatic | 9dpa | 44.83902863 | 22.91906383 | 33.87904623 | -0.974924115 |
| homeostatic | 9dpa | 21.96237191 | 0 | 10.98118595 | -6.988150598 |
| homeostatic | 9dpa | 23.77267986 | 104.1405314 | 63.95660563 | 2.128062112 |
| homeostatic | 9dpa | 87.03217783 | 108.5307534 | 97.78146561 | 0.311347374 |
| homeostatic | 9dpa | 28.33339041 | 56.74746619 | 42.5404283 | 1.005353326 |
| homeostatic | 9dpa | 124.3624055 | 85.46439029 | 104.9133979 | -0.542712531 |
| homeostatic | 9dpa | 0 | 24.16406555 | 12.08203277 | 6.985434408 |
| homeostatic | 9dpa | 21.93667255 | 0 | 10.96833628 | -6.98554233 |
| homeostatic | 9dpa | 56.82790435 | 7.060221041 | 31.9440627 | -3.003007817 |
| homeostatic | 9dpa | 68.05168149 | 50.04100156 | 59.04634153 | -0.429243465 |
| homeostatic | 9dpa | 13.54018742 | 92.73378964 | 53.13698853 | 2.775837809 |
| homeostatic | 9dpa | 13.54018742 | 92.73378964 | 53.13698853 | 2.775837809 |
| homeostatic | 9dpa | 13.54018742 | 92.73378964 | 53.13698853 | 2.775837809 |
| homeostatic | 9dpa | 83.62970024 | 44.61224527 | 64.12097275 | -0.895526245 |

| | | | | | |
|---|---|---|---|---|---|
| homeostatic | 9dpa | 58.99821694 | 106.3732405 | 82.68572871 | 0.850580215 |
| homeostatic | 9dpa | 69.65251582 | 6.010797295 | 37.83165656 | -3.510122226 |
| homeostatic | 9dpa | 143.7446692 | 36.30016816 | 90.02241866 | -1.982537018 |
| homeostatic | 9dpa | 128.653349 | 100.0574391 | 114.355394 | -0.370811968 |
| homeostatic | 9dpa | 704.8959549 | 601.2939967 | 653.0949758 | -0.232492308 |
| homeostatic | 9dpa | 0 | 24.07777038 | 12.03888519 | 6.979967361 |
| homeostatic | 9dpa | 4080.126133 | 4874.425175 | 4477.275654 | 0.256843721 |
| homeostatic | 9dpa | 21.84707954 | 0 | 10.92353977 | -6.980337783 |
| homeostatic | 9dpa | 105.1827304 | 23.1517143 | 64.16722237 | -2.180098398 |
| homeostatic | 9dpa | 0 | 24.07718635 | 12.03859318 | 6.978665484 |
| homeostatic | 9dpa | 328.2110574 | 436.810732 | 382.5108947 | 0.41116559 |
| homeostatic | 9dpa | 21.82504362 | 0 | 10.91252181 | -6.979144441 |
| homeostatic | 9dpa | 37.9536053 | 55.02363169 | 46.4886185 | 0.535266427 |
| homeostatic | 9dpa | 148.3398294 | 110.7667107 | 129.55327 | -0.421959761 |
| homeostatic | 9dpa | 0 | 23.98819252 | 11.99409626 | 6.975171704 |
| homeostatic | 9dpa | 379.052145 | 332.3179643 | 355.6850546 | -0.19235884 |
| homeostatic | 9dpa | 47.89917651 | 28.42980343 | 38.16448997 | -0.745771896 |
| homeostatic | 9dpa | 98.03977565 | 76.81106582 | 87.42542074 | -0.364003941 |
| homeostatic | 9dpa | 84.36214775 | 34.93110684 | 59.64662729 | -1.269233423 |
| homeostatic | 9dpa | 140.9752458 | 104.0385728 | 122.5069093 | -0.435412106 |
| homeostatic | 9dpa | 114.4597365 | 184.9070534 | 149.683395 | 0.690919924 |
| homeostatic | 9dpa | 71.68860523 | 52.01166811 | 61.85013667 | -0.459189476 |
| homeostatic | 9dpa | 21.74645417 | 0 | 10.87322709 | -6.973209614 |
| homeostatic | 9dpa | 37.98715584 | 24.50188732 | 31.24452158 | -0.647064817 |
| homeostatic | 9dpa | 123.4512502 | 78.58822476 | 101.0197375 | -0.659986607 |
| homeostatic | 9dpa | 35.19650053 | 3.005398648 | 19.10094959 | -3.50334298 |
| homeostatic | 9dpa | 803.3721045 | 545.5757054 | 674.473905 | -0.557846079 |
| homeostatic | 9dpa | 30.77615344 | 14.41552906 | 22.59584125 | -1.100241953 |
| homeostatic | 9dpa | 31.12975552 | 49.49130932 | 40.31053242 | 0.679832072 |
| homeostatic | 9dpa | 84.25781996 | 53.35864667 | 68.80823331 | -0.667125019 |
| homeostatic | 9dpa | 943.6727609 | 610.8187277 | 777.2457443 | -0.627697744 |
| homeostatic | 9dpa | 176.7317542 | 222.6936215 | 199.7126879 | 0.335701695 |
| homeostatic | 9dpa | 192.5885242 | 249.8198199 | 221.204172 | 0.375251478 |
| homeostatic | 9dpa | 29.90617677 | 46.48914915 | 38.19766296 | 0.627894618 |
| homeostatic | 9dpa | 160.3837784 | 253.982305 | 207.1830417 | 0.659047575 |
| homeostatic | 9dpa | 90.62529921 | 122.1742983 | 106.3997988 | 0.434682973 |
| homeostatic | 9dpa | 9.755765817 | 68.02800239 | 38.8918841 | 2.799691847 |
| homeostatic | 9dpa | 59.82713489 | 35.54798138 | 47.68755813 | -0.761668944 |
| homeostatic | 9dpa | 211.2614385 | 317.8704018 | 264.5659201 | 0.589112148 |
| homeostatic | 9dpa | 0 | 23.75195107 | 11.87597554 | 6.960912565 |
| homeostatic | 9dpa | 9334.712384 | 11424.03863 | 10379.3755 | 0.291327288 |
| homeostatic | 9dpa | 0 | 23.75866382 | 11.87933191 | 6.960160066 |
| homeostatic | 9dpa | 42.77754098 | 24.5190349 | 33.64828794 | -0.801817054 |
| homeostatic | 9dpa | 875.5072158 | 1145.878329 | 1010.692772 | 0.388995533 |
| homeostatic | 9dpa | 0 | 23.68337286 | 11.84168643 | 6.956531876 |

| | | | | | |
|---|---|---|---|---|---|
| homeostatic | 9dpa | 207.8541649 | 319.5215032 | 263.687834 | 0.617255275 |
| homeostatic | 9dpa | 50.21506747 | 75.34634218 | 62.78070483 | 0.593979092 |
| homeostatic | 9dpa | 0 | 23.69712328 | 11.84856164 | 6.95554641 |
| homeostatic | 9dpa | 47.81052545 | 12.83253965 | 30.32153255 | -1.916865021 |
| homeostatic | 9dpa | 2417.641244 | 3113.291165 | 2765.466205 | 0.365038567 |
| homeostatic | 9dpa | 5.45645617 | 65.46654462 | 35.4615004 | 3.583886399 |
| homeostatic | 9dpa | 143.0162869 | 175.4069057 | 159.2115963 | 0.286865117 |
| homeostatic | 9dpa | 44.12427818 | 91.7240437 | 67.92416094 | 1.058948559 |
| homeostatic | 9dpa | 26.23365727 | 7.712941126 | 16.9732992 | -1.79403904 |
| homeostatic | 9dpa | 443.3870332 | 225.6485549 | 334.517794 | -0.97464964 |
| homeostatic | 9dpa | 100.2788456 | 181.7711359 | 141.0249907 | 0.858265492 |
| homeostatic | 9dpa | 39.24458167 | 19.67987061 | 29.46222614 | -1.005570442 |
| homeostatic | 9dpa | 50.14694808 | 6.438291163 | 28.29261962 | -2.93398225 |
| homeostatic | 9dpa | 21.43415466 | 0 | 10.71707733 | -6.952709009 |
| homeostatic | 9dpa | 12.94456748 | 54.52830213 | 33.73643481 | 2.080858775 |
| homeostatic | 9dpa | 30880.40169 | 34658.00798 | 32769.20483 | 0.166618564 |
| homeostatic | 9dpa | 48.95083727 | 26.09453075 | 37.52268401 | -0.918463711 |
| homeostatic | 9dpa | 32.13446632 | 3.005398648 | 17.56993248 | -3.368133685 |
| homeostatic | 9dpa | 161.2638677 | 35.10711636 | 98.18549201 | -2.201742938 |
| homeostatic | 9dpa | 825.5502259 | 615.4558107 | 720.5030183 | -0.421938219 |
| homeostatic | 9dpa | 54.86164017 | 86.30742439 | 70.58453228 | 0.653563327 |
| homeostatic | 9dpa | 106.7094145 | 57.76045896 | 82.23493671 | -0.89161225 |
| homeostatic | 9dpa | 0 | 23.45643688 | 11.72821844 | 6.942479256 |
| homeostatic | 9dpa | 110.1036139 | 69.04260207 | 89.573108 | -0.668454585 |
| homeostatic | 9dpa | 0 | 23.46598994 | 11.73299497 | 6.941568394 |
| homeostatic | 9dpa | 45.27277557 | 66.04546087 | 55.65911822 | 0.538062114 |
| homeostatic | 9dpa | 99.36345421 | 58.54191729 | 78.95268575 | -0.759976415 |
| homeostatic | 9dpa | 57.46989277 | 32.66967446 | 45.06978362 | -0.823072913 |
| homeostatic | 9dpa | 72.08633865 | 114.0159112 | 93.0511249 | 0.656005642 |
| homeostatic | 9dpa | 210.3879995 | 139.8441519 | 175.1160757 | -0.589973439 |
| homeostatic | 9dpa | 67.92259129 | 103.4421738 | 85.68238256 | 0.604277563 |
| homeostatic | 9dpa | 61.37748136 | 27.10335128 | 44.24041632 | -1.178351012 |
| homeostatic | 9dpa | 847.3651791 | 667.373663 | 757.3694211 | -0.345239782 |
| homeostatic | 9dpa | 21.67343606 | 35.25737612 | 28.46540609 | 0.700003331 |
| homeostatic | 9dpa | 635.0779737 | 882.0968081 | 758.5873909 | 0.473693068 |
| homeostatic | 9dpa | 113.0118874 | 30.65232777 | 71.83210761 | -1.883242358 |
| homeostatic | 9dpa | 463.8855533 | 366.4808893 | 415.1832213 | -0.3408983 |
| homeostatic | 9dpa | 0 | 23.35764947 | 11.67882473 | 6.936491586 |
| homeostatic | 9dpa | 152.1660355 | 282.8173727 | 217.4917041 | 0.892413951 |
| homeostatic | 9dpa | 274.7445966 | 354.9138595 | 314.8292281 | 0.365852604 |
| homeostatic | 9dpa | 124.3871736 | 73.98027389 | 99.18372374 | -0.756931269 |
| homeostatic | 9dpa | 233.0651644 | 302.8127245 | 267.9389445 | 0.373929169 |
| homeostatic | 9dpa | 392.0171739 | 456.689117 | 424.3531455 | 0.216403782 |
| homeostatic | 9dpa | 184.1855168 | 225.082654 | 204.6340854 | 0.295850423 |
| homeostatic | 9dpa | 49.22097179 | 71.96971547 | 60.59534363 | 0.547970067 |

| | | | | | |
|---|---|---|---|---|---|
| homeostatic | 9dpa | 390.9800226 | 316.0780074 | 353.529015 | -0.30440639 |
| homeostatic | 9dpa | 0 | 23.23621916 | 11.61810958 | 6.928655696 |
| homeostatic | 9dpa | 913.0351465 | 1065.101422 | 989.0682844 | 0.223015527 |
| homeostatic | 9dpa | 21.06717192 | 0 | 10.53358596 | -6.92783626 |
| homeostatic | 9dpa | 0 | 23.19068288 | 11.59534144 | 6.926140011 |
| homeostatic | 9dpa | 22.12461585 | 59.37514374 | 40.7498798 | 1.420635227 |
| homeostatic | 9dpa | 117.2162474 | 67.34092577 | 92.27858661 | -0.797309298 |
| homeostatic | 9dpa | 6819.231952 | 8425.856598 | 7622.544275 | 0.305101411 |
| homeostatic | 9dpa | 118.9190226 | 180.3389253 | 149.628974 | 0.598303834 |
| homeostatic | 9dpa | 72.15264719 | 98.54998995 | 85.35131857 | 0.457182428 |
| homeostatic | 9dpa | 1629.309717 | 1307.94629 | 1468.628004 | -0.316911193 |
| homeostatic | 9dpa | 126.7730826 | 92.04969202 | 109.4113873 | -0.46895484 |
| homeostatic | 9dpa | 1023.269383 | 841.7571149 | 932.513249 | -0.278667544 |
| homeostatic | 9dpa | 1592.613444 | 1732.92997 | 1662.771707 | 0.122011951 |
| homeostatic | 9dpa | 236.2199835 | 287.1199183 | 261.6699509 | 0.279475046 |
| homeostatic | 9dpa | 1476.172694 | 1641.956764 | 1559.064729 | 0.154123391 |
| homeostatic | 9dpa | 92.96827081 | 124.8338574 | 108.9010641 | 0.417045537 |
| homeostatic | 9dpa | 35.18843512 | 67.92541013 | 51.55692263 | 0.948794915 |
| homeostatic | 9dpa | 20.97436495 | 0 | 10.48718247 | -6.921659228 |
| homeostatic | 9dpa | 3788.11966 | 4128.1273 | 3958.12348 | 0.124073954 |
| homeostatic | 9dpa | 1438.467092 | 1223.989832 | 1331.228462 | -0.235116329 |
| homeostatic | 9dpa | 113.5238839 | 265.4546641 | 189.489274 | 1.223207744 |
| homeostatic | 9dpa | 51.21238848 | 72.32470111 | 61.76854479 | 0.514360238 |
| homeostatic | 9dpa | 271.216079 | 221.8688242 | 246.5424516 | -0.29420837 |
| homeostatic | 9dpa | 166.9388665 | 216.6526868 | 191.7957767 | 0.379360833 |
| homeostatic | 9dpa | 187.2930356 | 156.4730013 | 171.8830184 | -0.259190673 |
| homeostatic | 9dpa | 0 | 23.07371351 | 11.53685676 | 6.917801985 |
| homeostatic | 9dpa | 15404.82095 | 17488.56214 | 16446.69154 | 0.182881989 |
| homeostatic | 9dpa | 56.1411045 | 37.34956277 | 46.74533364 | -0.592993535 |
| homeostatic | 9dpa | 74.46024555 | 112.7520048 | 93.60612519 | 0.601092199 |
| homeostatic | 9dpa | 0 | 23.0628638 | 11.5314319 | 6.916515295 |
| homeostatic | 9dpa | 100.2201916 | 46.17339898 | 73.19679531 | -1.114753138 |
| homeostatic | 9dpa | 368.8024298 | 309.7945593 | 339.2984946 | -0.24837944 |
| homeostatic | 9dpa | 61.41739389 | 44.17702655 | 52.79721022 | -0.485463142 |
| homeostatic | 9dpa | 119.1398065 | 54.7902571 | 86.96503179 | -1.119057979 |
| homeostatic | 9dpa | 51.21754547 | 31.54996997 | 41.38375772 | -0.687268203 |
| homeostatic | 9dpa | 625.3718132 | 507.4722817 | 566.4220475 | -0.301380948 |
| homeostatic | 9dpa | 102.8120032 | 260.5153314 | 181.6636673 | 1.340908102 |
| homeostatic | 9dpa | 376.13904 | 471.3112284 | 423.7251342 | 0.326628504 |
| homeostatic | 9dpa | 71.67400379 | 100.0881239 | 85.88106384 | 0.471103436 |
| homeostatic | 9dpa | 196.0832951 | 165.8262691 | 180.9547821 | -0.248746479 |
| homeostatic | 9dpa | 1196.082332 | 1362.058196 | 1279.070264 | 0.188716992 |
| homeostatic | 9dpa | 75.09659152 | 122.4097139 | 98.75315273 | 0.704352352 |
| homeostatic | 9dpa | 484.4199669 | 545.8127625 | 515.1163647 | 0.173741697 |
| homeostatic | 9dpa | 0 | 22.96533587 | 11.48266793 | 6.910347519 |

| | | | | | |
|---|---|---|---|---|---|
| homeostatic | 9dpa | 144.4331604 | 243.1730014 | 193.8030809 | 0.75225374 |
| homeostatic | 9dpa | 2229.952853 | 1757.097353 | 1993.525103 | -0.344073352 |
| homeostatic | 9dpa | 241.1172369 | 154.6796196 | 197.8984282 | -0.639208341 |
| homeostatic | 9dpa | 61.38751452 | 40.90927754 | 51.14839603 | -0.595821684 |
| homeostatic | 9dpa | 169.05329 | 42.53188098 | 105.7925855 | -1.985316821 |
| homeostatic | 9dpa | 47.44106542 | 11.81954082 | 29.63030312 | -1.980852048 |
| homeostatic | 9dpa | 0 | 22.88390704 | 11.44195352 | 6.905126504 |
| homeostatic | 9dpa | 105.1482325 | 137.9239767 | 121.5361046 | 0.394782377 |
| homeostatic | 9dpa | 3401.177219 | 3972.651479 | 3686.914349 | 0.224664968 |
| homeostatic | 9dpa | 20.74886577 | 0 | 10.37443289 | -6.906062516 |
| homeostatic | 9dpa | 32.69960303 | 48.02509122 | 40.36234712 | 0.556061236 |
| homeostatic | 9dpa | 32.03742288 | 7.286608597 | 19.66201574 | -2.132379012 |
| homeostatic | 9dpa | 394.5430829 | 584.5067571 | 489.52492 | 0.569008479 |
| homeostatic | 9dpa | 459.2192025 | 387.9716811 | 423.5954418 | -0.243419836 |
| homeostatic | 9dpa | 20.72392186 | 0 | 10.36196093 | -6.903696894 |
| homeostatic | 9dpa | 0 | 22.80345061 | 11.4017253 | 6.901986938 |
| homeostatic | 9dpa | 258.3076833 | 180.447843 | 219.3777632 | -0.515637652 |
| homeostatic | 9dpa | 1142.12561 | 1346.116955 | 1244.121282 | 0.236552707 |
| homeostatic | 9dpa | 22.37592207 | 40.96162633 | 31.6687742 | 0.885672462 |
| homeostatic | 9dpa | 0 | 22.79613045 | 11.39806523 | 6.900486728 |
| homeostatic | 9dpa | 297.6592888 | 122.9966367 | 210.3279627 | -1.274637913 |
| homeostatic | 9dpa | 20.66321568 | 0 | 10.33160784 | -6.900241573 |
| homeostatic | 9dpa | 965.3053916 | 1223.93395 | 1094.619671 | 0.341395666 |
| homeostatic | 9dpa | 0 | 22.72860113 | 11.36430056 | 6.896817799 |
| homeostatic | 9dpa | 60.13645204 | 93.60693226 | 76.87169215 | 0.643882442 |
| homeostatic | 9dpa | 722.59099 | 867.7714635 | 795.1812267 | 0.261663898 |
| homeostatic | 9dpa | 248.2558241 | 193.1342174 | 220.6950208 | -0.359128367 |
| homeostatic | 9dpa | 20.60937686 | 0 | 10.30468843 | -6.896417628 |
| homeostatic | 9dpa | 20.60937686 | 0 | 10.30468843 | -6.896417628 |
| homeostatic | 9dpa | 316.089088 | 388.1356414 | 352.1123647 | 0.292068405 |
| homeostatic | 9dpa | 234.8576668 | 343.4100165 | 289.1338416 | 0.550078214 |
| homeostatic | 9dpa | 634.2528994 | 340.6564521 | 487.4546757 | -0.89627177 |
| homeostatic | 9dpa | 91.67451254 | 64.83228114 | 78.25339684 | -0.505677652 |
| homeostatic | 9dpa | 267.7354047 | 219.789596 | 243.7625003 | -0.286331631 |
| homeostatic | 9dpa | 23.71050929 | 112.7994736 | 68.25499144 | 2.249214769 |
| homeostatic | 9dpa | 197.3261944 | 244.739596 | 221.0328952 | 0.30493576 |
| homeostatic | 9dpa | 26.22380178 | 47.11811654 | 36.67095916 | 0.840835862 |
| homeostatic | 9dpa | 20.55703594 | 0 | 10.27851797 | -6.891797041 |
| homeostatic | 9dpa | 0 | 22.63009802 | 11.31504901 | 6.889016823 |
| homeostatic | 9dpa | 334.6605756 | 242.5558941 | 288.6082348 | -0.466655072 |
| homeostatic | 9dpa | 157.7572656 | 89.56756975 | 123.6624177 | -0.821340117 |
| homeostatic | 9dpa | 17.86901072 | 87.00918394 | 52.43909733 | 2.279433425 |
| homeostatic | 9dpa | 56.06698023 | 35.99310195 | 46.03004109 | -0.632461942 |
| homeostatic | 9dpa | 0 | 22.57830883 | 11.28915442 | 6.88572529 |
| homeostatic | 9dpa | 1.352995049 | 34.31016686 | 17.83158095 | 4.636713019 |

| | | | | | |
|---|---|---|---|---|---|
| homeostatic | 9dpa | 244.7127226 | 185.6713749 | 215.1920488 | -0.393023943 |
| homeostatic | 9dpa | 32.61126647 | 46.49814001 | 39.55470324 | 0.524736251 |
| homeostatic | 9dpa | 897.5608134 | 1007.007096 | 952.2839548 | 0.163748383 |
| homeostatic | 9dpa | 79.81794003 | 19.12956545 | 49.47375274 | -2.065217648 |
| homeostatic | 9dpa | 63.17393042 | 35.71260464 | 49.44326753 | -0.826291878 |
| homeostatic | 9dpa | 201.4013502 | 230.9232765 | 216.1623133 | 0.199126068 |
| homeostatic | 9dpa | 176.4955454 | 74.63655352 | 125.5660495 | -1.238908919 |
| homeostatic | 9dpa | 162.7751165 | 87.84824586 | 125.3116812 | -0.890002505 |
| homeostatic | 9dpa | 19.41032703 | 31.06675503 | 25.23854103 | 0.661096172 |
| homeostatic | 9dpa | 156.9975344 | 105.0979418 | 131.0477381 | -0.572220775 |
| homeostatic | 9dpa | 55.19485813 | 103.7134313 | 79.4541447 | 0.908601161 |
| homeostatic | 9dpa | 65.57910497 | 85.06799799 | 75.32355148 | 0.385779099 |
| homeostatic | 9dpa | 93.09671188 | 46.83226912 | 69.9644905 | -0.985353443 |
| homeostatic | 9dpa | 0 | 22.38421332 | 11.19210666 | 6.874224363 |
| homeostatic | 9dpa | 67.57095325 | 94.3306306 | 80.95079192 | 0.479493116 |
| homeostatic | 9dpa | 42.25623812 | 18.71656264 | 30.48640038 | -1.166386544 |
| homeostatic | 9dpa | 571.0609857 | 343.1542005 | 457.1075931 | -0.736044788 |
| homeostatic | 9dpa | 78.20941866 | 47.45107778 | 62.83024822 | -0.718499795 |
| homeostatic | 9dpa | 96.16269585 | 127.5306886 | 111.8466922 | 0.409745462 |
| homeostatic | 9dpa | 0 | 22.30607999 | 11.15303999 | 6.869132542 |
| homeostatic | 9dpa | 57.12726234 | 86.24977785 | 71.6885201 | 0.588411468 |
| homeostatic | 9dpa | 103.4380314 | 135.3323352 | 119.3851833 | 0.390652203 |
| homeostatic | 9dpa | 0 | 22.27766863 | 11.13883431 | 6.868521796 |
| homeostatic | 9dpa | 11.89736771 | 28.25189304 | 20.07463037 | 1.252434528 |
| homeostatic | 9dpa | 140.712282 | 103.2915549 | 122.0019184 | -0.442891788 |
| homeostatic | 9dpa | 272.2776305 | 180.6486772 | 226.4631539 | -0.592313067 |
| homeostatic | 9dpa | 46.54062307 | 28.90679294 | 37.72370801 | -0.697077541 |
| homeostatic | 9dpa | 0 | 22.21037908 | 11.10518954 | 6.862886564 |
| homeostatic | 9dpa | 328.1629875 | 279.2356624 | 303.6993249 | -0.240167798 |
| homeostatic | 9dpa | 98.61777888 | 67.92536288 | 83.27157088 | -0.527420702 |
| homeostatic | 9dpa | 28.65687304 | 13.88694953 | 21.27191128 | -1.067813528 |
| homeostatic | 9dpa | 0 | 22.17395527 | 11.08697764 | 6.86156464 |
| homeostatic | 9dpa | 125.1710524 | 287.5249428 | 206.3479976 | 1.198362767 |
| homeostatic | 9dpa | 20.12404644 | 0 | 10.06202322 | -6.862048747 |
| homeostatic | 9dpa | 54.5687565 | 7.614663485 | 31.09170999 | -2.856313927 |
| homeostatic | 9dpa | 116.1687454 | 71.97518442 | 94.07196493 | -0.694813501 |
| homeostatic | 9dpa | 9.39164599 | 69.4755399 | 39.43359294 | 2.889832615 |
| homeostatic | 9dpa | 628.459922 | 1044.719451 | 836.5896866 | 0.73219859 |
| homeostatic | 9dpa | 300.4145715 | 361.4746771 | 330.9446243 | 0.268957146 |
| homeostatic | 9dpa | 20.09396461 | 0 | 10.0469823 | -6.859189612 |
| homeostatic | 9dpa | 1106.166393 | 2567.175568 | 1836.670981 | 1.21472914 |
| homeostatic | 9dpa | 37.27849558 | 25.01869143 | 31.14859351 | -0.588979413 |
| homeostatic | 9dpa | 335.5790665 | 144.6324717 | 240.1057691 | -1.212750655 |
| homeostatic | 9dpa | 20.06150492 | 0 | 10.03075246 | -6.857280292 |
| homeostatic | 9dpa | 2611.976563 | 2243.196165 | 2427.586364 | -0.220506292 |

| | | | | | |
|---|---|---|---|---|---|
| homeostatic | 9dpa | 369.2947279 | 411.2771234 | 390.2859256 | 0.154133884 |
| homeostatic | 9dpa | 97.72137984 | 23.70900083 | 60.71519034 | -2.037210481 |
| homeostatic | 9dpa | 0 | 22.07671242 | 11.03835621 | 6.853484934 |
| homeostatic | 9dpa | 237.1428156 | 145.8510675 | 191.4969416 | -0.698945009 |
| homeostatic | 9dpa | 12195.61212 | 14472.4912 | 13334.05166 | 0.24713997 |
| homeostatic | 9dpa | 338.6612834 | 272.2902828 | 305.4757831 | -0.308212262 |
| homeostatic | 9dpa | 466.3790607 | 407.3439826 | 436.8615217 | -0.189726506 |
| homeostatic | 9dpa | 19.98671815 | 0 | 9.993359077 | -6.852220936 |
| homeostatic | 9dpa | 0 | 22.0249989 | 11.01249945 | 6.850917662 |
| homeostatic | 9dpa | 20.00060853 | 0 | 10.00030427 | -6.852195848 |
| homeostatic | 9dpa | 29.63280774 | 15.49494747 | 22.5638776 | -0.910019178 |
| homeostatic | 9dpa | 96.44052 | 67.4738559 | 81.95718795 | -0.504479662 |
| homeostatic | 9dpa | 65.14205257 | 47.5007477 | 56.32140013 | -0.465550406 |
| homeostatic | 9dpa | 469.2955668 | 534.6790078 | 501.9872873 | 0.192923947 |
| homeostatic | 9dpa | 29.98875206 | 61.96079968 | 45.97477587 | 1.042454936 |
| homeostatic | 9dpa | 1375.035778 | 1553.6943 | 1464.365039 | 0.17801486 |
| homeostatic | 9dpa | 7.556653762 | 33.42190354 | 20.48927865 | 2.149714888 |
| homeostatic | 9dpa | 653.8265812 | 457.2939912 | 555.5602862 | -0.515213373 |
| homeostatic | 9dpa | 87.93928707 | 64.42343427 | 76.18136067 | -0.452550144 |
| homeostatic | 9dpa | 105.1337996 | 79.99542729 | 92.56461343 | -0.391396756 |
| homeostatic | 9dpa | 235.2331086 | 95.13686734 | 165.184988 | -1.30332611 |
| homeostatic | 9dpa | 252.5563223 | 198.170709 | 225.3635157 | -0.353192858 |
| homeostatic | 9dpa | 630.6811484 | 826.5708244 | 728.6259864 | 0.389812371 |
| homeostatic | 9dpa | 36.38682511 | 69.22232397 | 52.80457454 | 0.924991097 |
| homeostatic | 9dpa | 77.22860715 | 54.25238429 | 65.74049572 | -0.515137031 |
| homeostatic | 9dpa | 49.2589711 | 166.0659012 | 107.6624361 | 1.755356991 |
| homeostatic | 9dpa | 65.94572064 | 30.97923644 | 48.46247854 | -1.083038 |
| homeostatic | 9dpa | 304.5383609 | 356.0874419 | 330.3129014 | 0.220982133 |
| homeostatic | 9dpa | 19.81758696 | 0 | 9.908793482 | -6.839629284 |
| homeostatic | 9dpa | 1471.134562 | 1207.53251 | 1339.333536 | -0.284508644 |
| homeostatic | 9dpa | 0 | 21.84047097 | 10.92023548 | 6.837943863 |
| homeostatic | 9dpa | 27.61388831 | 85.26552421 | 56.43970626 | 1.623826327 |
| homeostatic | 9dpa | 1725.516345 | 1451.944094 | 1588.73022 | -0.248986727 |
| homeostatic | 9dpa | 38.64008106 | 21.23565726 | 29.93786916 | -0.844757879 |
| homeostatic | 9dpa | 294.0452103 | 219.9377355 | 256.9914729 | -0.423081087 |
| homeostatic | 9dpa | 149.1301068 | 263.428428 | 206.2792674 | 0.822031558 |
| homeostatic | 9dpa | 454.0816515 | 384.8165884 | 419.4491199 | -0.243101362 |
| homeostatic | 9dpa | 101.433772 | 128.9879165 | 115.2108443 | 0.35450437 |
| homeostatic | 9dpa | 137.2469575 | 103.1027363 | 120.1748469 | -0.408190026 |
| homeostatic | 9dpa | 0 | 21.74481731 | 10.87240865 | 6.833324461 |
| homeostatic | 9dpa | 83.01709724 | 107.7324566 | 95.3747769 | 0.365924693 |
| homeostatic | 9dpa | 183.3458813 | 269.0763315 | 226.2111064 | 0.555821313 |
| homeostatic | 9dpa | 120.6254506 | 96.92383459 | 108.7746426 | -0.316416333 |
| homeostatic | 9dpa | 139.1069204 | 369.2773669 | 254.1921437 | 1.408283411 |
| homeostatic | 9dpa | 755.5724461 | 846.7409504 | 801.1566982 | 0.15987486 |

| | | | | | |
|---|---|---|---|---|---|
| homeostatic | 9dpa | 259.5955106 | 215.0226899 | 237.3091002 | -0.26327525 |
| homeostatic | 9dpa | 89.10244459 | 67.71385425 | 78.40814942 | -0.391736923 |
| homeostatic | 9dpa | 58.043574 | 42.30202043 | 50.17279722 | -0.462880047 |
| homeostatic | 9dpa | 135.2983308 | 69.20654847 | 102.2524396 | -0.96486106 |
| homeostatic | 9dpa | 157.9689295 | 129.0503107 | 143.5096201 | -0.288601991 |
| homeostatic | 9dpa | 129.6971409 | 173.9031528 | 151.8001469 | 0.427345967 |
| homeostatic | 9dpa | 249.9328692 | 696.7038375 | 473.3183534 | 1.47876087 |
| homeostatic | 9dpa | 204.0349459 | 155.9069035 | 179.9709247 | -0.382702975 |
| homeostatic | 9dpa | 99.70621688 | 79.1938559 | 89.45003639 | -0.344061673 |
| homeostatic | 9dpa | 144.9701496 | 101.3963179 | 123.1832338 | -0.521398327 |
| homeostatic | 9dpa | 381.2344876 | 531.8776174 | 456.5560525 | 0.479212809 |
| homeostatic | 9dpa | 0 | 21.60422952 | 10.80211476 | 6.82223332 |
| homeostatic | 9dpa | 14.5303364 | 104.4784138 | 59.5043751 | 2.845240117 |
| homeostatic | 9dpa | 0 | 21.5622205 | 10.78111025 | 6.82020036 |
| homeostatic | 9dpa | 109.8739159 | 75.12781258 | 92.50086425 | -0.544806159 |
| homeostatic | 9dpa | 679.5450019 | 836.1237154 | 757.8343587 | 0.29742968 |
| homeostatic | 9dpa | 41.10510978 | 27.78897391 | 34.44704184 | -0.583693839 |
| homeostatic | 9dpa | 283.6577342 | 118.5080123 | 201.0828733 | -1.258386627 |
| homeostatic | 9dpa | 116.8502752 | 64.22309256 | 90.53668388 | -0.867367777 |
| homeostatic | 9dpa | 985.2597122 | 1154.165899 | 1069.712806 | 0.229887305 |
| homeostatic | 9dpa | 682.5355652 | 837.8296302 | 760.1825977 | 0.297640224 |
| homeostatic | 9dpa | 375.5618776 | 329.0074909 | 352.2846842 | -0.19025019 |
| homeostatic | 9dpa | 28.32189785 | 58.9722233 | 43.64706057 | 1.057914842 |
| homeostatic | 9dpa | 51.85542083 | 150.2887915 | 101.0721061 | 1.535405076 |
| homeostatic | 9dpa | 148.7992083 | 72.58956325 | 110.6943858 | -1.029775572 |
| homeostatic | 9dpa | 18.40826114 | 63.38705196 | 40.89765655 | 1.78002496 |
| homeostatic | 9dpa | 16.42077013 | 41.13965399 | 28.78021206 | 1.326915622 |
| homeostatic | 9dpa | 803.5428189 | 924.8154575 | 864.1791382 | 0.206207284 |
| homeostatic | 9dpa | 67652.93388 | 80393.63483 | 74023.28435 | 0.248950676 |
| homeostatic | 9dpa | 34.58045951 | 20.51717139 | 27.54881545 | -0.751067336 |
| homeostatic | 9dpa | 481.6146062 | 398.4020272 | 440.0083167 | -0.276736396 |
| homeostatic | 9dpa | 66.70784047 | 159.7414567 | 113.2246486 | 1.262725297 |
| homeostatic | 9dpa | 93.07154495 | 53.6622761 | 73.36691053 | -0.78470995 |
| homeostatic | 9dpa | 1442.606228 | 1616.166813 | 1529.386521 | 0.164942783 |
| homeostatic | 9dpa | 20.47065207 | 135.8947294 | 78.18269075 | 2.728694303 |
| homeostatic | 9dpa | 122.2558216 | 99.99529056 | 111.1255561 | -0.285666467 |
| homeostatic | 9dpa | 86.84576238 | 43.62173155 | 65.23374696 | -0.987927769 |
| homeostatic | 9dpa | 36.03029512 | 20.65442297 | 28.34235905 | -0.823644981 |
| homeostatic | 9dpa | 19.38800071 | 0 | 9.694000353 | -6.807543806 |
| homeostatic | 9dpa | 576.6741249 | 746.1709602 | 661.4225426 | 0.372154375 |
| homeostatic | 9dpa | 190.1121677 | 242.3967023 | 216.254435 | 0.350310506 |
| homeostatic | 9dpa | 19.36658861 | 0 | 9.683294307 | -6.806403452 |
| homeostatic | 9dpa | 34.08255428 | 49.25112369 | 41.66683898 | 0.522679734 |
| homeostatic | 9dpa | 0 | 21.30553102 | 10.65276551 | 6.804198089 |
| homeostatic | 9dpa | 2185.59145 | 2595.08967 | 2390.34056 | 0.248123175 |

| | | | | | |
|---|---|---|---|---|---|
| homeostatic | 9dpa | 1048.814689 | 1239.193359 | 1144.004024 | 0.241684706 |
| homeostatic | 9dpa | 2450.337326 | 2986.993989 | 2718.665658 | 0.285889779 |
| homeostatic | 9dpa | 165.4525125 | 41.06715365 | 103.2598331 | -2.00565199 |
| homeostatic | 9dpa | 28.14731289 | 56.94065531 | 42.5439841 | 1.0214363 |
| homeostatic | 9dpa | 130.1167667 | 60.97808311 | 95.54742489 | -1.08856907 |
| homeostatic | 9dpa | 417.0569932 | 343.9599411 | 380.5084672 | -0.276947865 |
| homeostatic | 9dpa | 33.19781816 | 54.64990737 | 43.92386277 | 0.717316172 |
| homeostatic | 9dpa | 0 | 21.25747456 | 10.62873728 | 6.798669745 |
| homeostatic | 9dpa | 684.666851 | 788.3722643 | 736.5195577 | 0.204561905 |
| homeostatic | 9dpa | 537.6519062 | 453.4038436 | 495.5278749 | -0.246800674 |
| homeostatic | 9dpa | 94.85423983 | 115.6191796 | 105.2367097 | 0.294689158 |
| homeostatic | 9dpa | 756.4227246 | 634.204247 | 695.3134858 | -0.255189782 |
| homeostatic | 9dpa | 79.19076516 | 113.9900331 | 96.59039914 | 0.520885784 |
| homeostatic | 9dpa | 39.37042223 | 87.92666633 | 63.64854428 | 1.154094105 |
| homeostatic | 9dpa | 0 | 21.20568536 | 10.60284268 | 6.795166335 |
| homeostatic | 9dpa | 76.56219136 | 164.3883382 | 120.4752648 | 1.103657347 |
| homeostatic | 9dpa | 606.7947283 | 382.714019 | 494.7543736 | -0.662573931 |
| homeostatic | 9dpa | 23.06619746 | 47.93052111 | 35.49835928 | 1.066595424 |
| homeostatic | 9dpa | 6090.609859 | 7156.769452 | 6623.689655 | 0.232911976 |
| homeostatic | 9dpa | 294.3153593 | 369.9442181 | 332.1297887 | 0.328502878 |
| homeostatic | 9dpa | 52.91474496 | 108.1718426 | 80.5432938 | 1.029440612 |
| homeostatic | 9dpa | 145.844628 | 93.86088059 | 119.8527543 | -0.626517759 |
| homeostatic | 9dpa | 3657.352089 | 2730.709063 | 3194.030576 | -0.421299281 |
| homeostatic | 9dpa | 0 | 21.13174662 | 10.56587331 | 6.790288724 |
| homeostatic | 9dpa | 110.131975 | 145.9171582 | 128.0245666 | 0.39914272 |
| homeostatic | 9dpa | 88.84512979 | 63.41917384 | 76.13215181 | -0.486535137 |
| homeostatic | 9dpa | 85.1677818 | 67.08455231 | 76.12616706 | -0.355616507 |
| homeostatic | 9dpa | 646.3109291 | 407.2964352 | 526.8036822 | -0.665267639 |
| homeostatic | 9dpa | 60.15743542 | 45.57980155 | 52.86861849 | -0.40268106 |
| homeostatic | 9dpa | 30.90280508 | 57.18534102 | 44.04407305 | 0.89559661 |
| homeostatic | 9dpa | 20.36548846 | 35.15871245 | 27.76210045 | 0.786442649 |
| homeostatic | 9dpa | 39.55804162 | 27.2092481 | 33.38364486 | -0.539248925 |
| homeostatic | 9dpa | 3.833485973 | 39.14282293 | 21.48815445 | 3.332951961 |
| homeostatic | 9dpa | 19.109787 | 0 | 9.554893501 | -6.786691256 |
| homeostatic | 9dpa | 4.417131185 | 50.06506223 | 27.24109671 | 3.502028342 |
| homeostatic | 9dpa | 638.6564728 | 525.914589 | 582.2855309 | -0.277300586 |
| homeostatic | 9dpa | 207.6125896 | 97.19334242 | 152.402966 | -1.095634086 |
| homeostatic | 9dpa | 73.33195719 | 52.80891694 | 63.07043707 | -0.48813479 |
| homeostatic | 9dpa | 173.0944433 | 141.8303287 | 157.462386 | -0.276395126 |
| homeostatic | 9dpa | 19.05583792 | 0 | 9.527918959 | -6.783095603 |
| homeostatic | 9dpa | 126.7825771 | 75.26803558 | 101.0253064 | -0.754645988 |
| homeostatic | 9dpa | 23.54038574 | 43.75423011 | 33.64730792 | 0.893250437 |
| homeostatic | 9dpa | 75.76331327 | 11.12937693 | 43.4463451 | -2.773611184 |
| homeostatic | 9dpa | 408.4259596 | 332.7301312 | 370.5780454 | -0.297479114 |
| homeostatic | 9dpa | 203.6356549 | 14.45420722 | 109.0449311 | -3.818761254 |

| | | | | | |
|---|---|---|---|---|---|
| homeostatic | 9dpa | 80.80097475 | 112.1868141 | 96.49389443 | 0.475984418 |
| homeostatic | 9dpa | 826.4470349 | 924.5261337 | 875.4865843 | 0.165287115 |
| homeostatic | 9dpa | 32.40928138 | 17.30866513 | 24.85897325 | -0.910148942 |
| homeostatic | 9dpa | 213.1043349 | 265.6829564 | 239.3936456 | 0.322356048 |
| homeostatic | 9dpa | 80.82260644 | 13.12645764 | 46.97453204 | -2.612351988 |
| homeostatic | 9dpa | 89.84724778 | 43.76381129 | 66.80552954 | -1.04362582 |
| homeostatic | 9dpa | 103.3274005 | 178.5048774 | 140.9161389 | 0.78974192 |
| homeostatic | 9dpa | 100.3524034 | 77.74564883 | 89.04902613 | -0.370802214 |
| homeostatic | 9dpa | 449.4851714 | 339.6451203 | 394.5651459 | -0.407859835 |
| homeostatic | 9dpa | 1950.201932 | 1709.200228 | 1829.70108 | -0.189146298 |
| homeostatic | 9dpa | 342.5507756 | 201.7244671 | 272.1376214 | -0.76174327 |
| homeostatic | 9dpa | 342.0611201 | 508.3341009 | 425.1976105 | 0.570491301 |
| homeostatic | 9dpa | 389.7094078 | 307.6279493 | 348.6686785 | -0.342439999 |
| homeostatic | 9dpa | 23.3841412 | 84.02761113 | 53.70587616 | 1.84576562 |
| homeostatic | 9dpa | 923.867909 | 1079.887909 | 1001.877909 | 0.223493704 |
| homeostatic | 9dpa | 106.7281007 | 30.13544727 | 68.43177399 | -1.816512611 |
| homeostatic | 9dpa | 18690.93177 | 21432.68822 | 20061.80999 | 0.197594551 |
| homeostatic | 9dpa | 8.039980516 | 48.97367106 | 28.50682579 | 2.609106969 |
| homeostatic | 9dpa | 588.1006014 | 425.0656005 | 506.583101 | -0.467828287 |
| homeostatic | 9dpa | 1073.070063 | 866.3027806 | 969.6864219 | -0.307241625 |
| homeostatic | 9dpa | 2890.669958 | 3317.519081 | 3104.094519 | 0.198104316 |
| homeostatic | 9dpa | 273.7489547 | 398.2774113 | 336.013183 | 0.53735269 |
| homeostatic | 9dpa | 153.7501401 | 323.4295561 | 238.5898481 | 1.072343673 |
| homeostatic | 9dpa | 695.305775 | 602.5572028 | 648.9314889 | -0.202709832 |
| homeostatic | 9dpa | 184.7720555 | 80.24233936 | 132.5071974 | -1.200453356 |
| homeostatic | 9dpa | 247500.5434 | 315888.8629 | 281694.7032 | 0.351985215 |
| homeostatic | 9dpa | 82.62398419 | 54.73747462 | 68.6807294 | -0.581439955 |
| homeostatic | 9dpa | 18.88951247 | 0 | 9.444756234 | -6.769708988 |
| homeostatic | 9dpa | 18.88951247 | 0 | 9.444756234 | -6.769708988 |
| homeostatic | 9dpa | 18.87751679 | 0 | 9.438758394 | -6.769602743 |
| homeostatic | 9dpa | 132.4814318 | 76.6149513 | 104.5481915 | -0.791206788 |
| homeostatic | 9dpa | 14.81910023 | 67.54767713 | 41.18338868 | 2.192860936 |
| homeostatic | 9dpa | 94.4140361 | 183.535372 | 138.974704 | 0.954647068 |
| homeostatic | 9dpa | 81.79302148 | 45.98917731 | 63.89109939 | -0.841352932 |
| homeostatic | 9dpa | 45.0267342 | 3.779863182 | 24.40329869 | -3.572477059 |
| homeostatic | 9dpa | 373.6365353 | 269.4199656 | 321.5282505 | -0.468988367 |
| homeostatic | 9dpa | 182.3408118 | 223.2165769 | 202.7786944 | 0.293368476 |
| homeostatic | 9dpa | 11.54030828 | 76.92654822 | 44.23342825 | 2.738645054 |
| homeostatic | 9dpa | 40.82393185 | 72.80870978 | 56.81632081 | 0.840365063 |
| homeostatic | 9dpa | 386.0563606 | 262.2604233 | 324.158392 | -0.557924315 |
| homeostatic | 9dpa | 22.94858363 | 47.24883502 | 35.09870932 | 1.032720678 |
| homeostatic | 9dpa | 283.4467519 | 189.2626091 | 236.3546805 | -0.579536813 |
| homeostatic | 9dpa | 308.6457209 | 230.2002124 | 269.4229666 | -0.420675992 |
| homeostatic | 9dpa | 82.9147946 | 120.9747489 | 101.9447718 | 0.547191674 |
| homeostatic | 9dpa | 351.5932936 | 155.8780728 | 253.7356832 | -1.172650984 |

| | | | | | |
|---|---|---|---|---|---|
| homeostatic | 9dpa | 12.2267635 | 25.67940909 | 18.95308629 | 1.077676398 |
| homeostatic | 9dpa | 31.07465018 | 48.79653597 | 39.93559307 | 0.642179576 |
| homeostatic | 9dpa | 152.5413359 | 63.13105466 | 107.8361953 | -1.271622704 |
| homeostatic | 9dpa | 4860.743628 | 5333.546813 | 5097.14522 | 0.13452112 |
| homeostatic | 9dpa | 211.3667757 | 119.4388241 | 165.4027999 | -0.819418158 |
| homeostatic | 9dpa | 211.7672452 | 182.212791 | 196.9900181 | -0.218589962 |
| homeostatic | 9dpa | 337.7657188 | 295.903192 | 316.8344554 | -0.196242665 |
| homeostatic | 9dpa | 62.40177243 | 47.35585387 | 54.87881315 | -0.38608164 |
| homeostatic | 9dpa | 96.8413255 | 78.10565738 | 87.47349144 | -0.308625817 |
| homeostatic | 9dpa | 18.66805518 | 0 | 9.334027588 | -6.753738171 |
| homeostatic | 9dpa | 18.66805518 | 0 | 9.334027588 | -6.753738171 |
| homeostatic | 9dpa | 18.66805518 | 0 | 9.334027588 | -6.753738171 |
| homeostatic | 9dpa | 49.34862015 | 95.93778141 | 72.64320078 | 0.958431154 |
| homeostatic | 9dpa | 62.16374991 | 24.25347212 | 43.20861101 | -1.342679525 |
| homeostatic | 9dpa | 129.9024069 | 82.67674523 | 106.2895761 | -0.641272633 |
| homeostatic | 9dpa | 228.7022661 | 320.0301288 | 274.3661974 | 0.485845224 |
| homeostatic | 9dpa | 1259.889528 | 1112.1411 | 1186.015314 | -0.179866805 |
| homeostatic | 9dpa | 71.11386301 | 39.07975839 | 55.0968107 | -0.869387202 |
| homeostatic | 9dpa | 84.66936379 | 106.2923874 | 95.48087559 | 0.324712376 |
| homeostatic | 9dpa | 75.71156567 | 166.4216867 | 121.0666262 | 1.136511976 |
| homeostatic | 9dpa | 132.8594417 | 56.06734347 | 94.46339261 | -1.24252146 |
| homeostatic | 9dpa | 92.63129919 | 64.24926849 | 78.44028384 | -0.534151907 |
| homeostatic | 9dpa | 215.4742728 | 163.9827983 | 189.7285355 | -0.399523039 |
| homeostatic | 9dpa | 4091.453657 | 3638.150125 | 3864.801891 | -0.169484843 |
| homeostatic | 9dpa | 87.19097585 | 30.52618562 | 58.85858074 | -1.513250011 |
| homeostatic | 9dpa | 140.2307483 | 104.1580825 | 122.1944154 | -0.427839131 |
| homeostatic | 9dpa | 5243.916618 | 4594.171673 | 4919.044146 | -0.190695359 |
| homeostatic | 9dpa | 49.04706616 | 16.81599351 | 32.93152983 | -1.551823736 |
| homeostatic | 9dpa | 20.2301032 | 33.46460737 | 26.84735529 | 0.725787784 |
| homeostatic | 9dpa | 129.0815822 | 98.50092264 | 113.7912524 | -0.385615534 |
| homeostatic | 9dpa | 61.75085523 | 101.9991192 | 81.87498723 | 0.724618115 |
| homeostatic | 9dpa | 146.542486 | 203.6645379 | 175.103512 | 0.479359776 |
| homeostatic | 9dpa | 113.2185382 | 84.27528067 | 98.74690943 | -0.41857867 |
| homeostatic | 9dpa | 21.99929573 | 55.18849572 | 38.59389572 | 1.31849706 |
| homeostatic | 9dpa | 34.04018458 | 13.23239194 | 23.63628826 | -1.344366437 |
| homeostatic | 9dpa | 435.0437126 | 520.1255142 | 477.5846134 | 0.255177836 |
| homeostatic | 9dpa | 3533.341898 | 4264.723144 | 3899.032521 | 0.271462043 |
| homeostatic | 9dpa | 406.3981785 | 595.7291589 | 501.0636687 | 0.552681964 |
| homeostatic | 9dpa | 62.73522623 | 158.8286418 | 110.781934 | 1.342078499 |
| homeostatic | 9dpa | 22.84309393 | 33.90139624 | 28.37224508 | 0.574945067 |
| homeostatic | 9dpa | 18.442556 | 0 | 9.221278 | -6.736204643 |
| homeostatic | 9dpa | 36.59042343 | 129.7761901 | 83.18330678 | 1.825849269 |
| homeostatic | 9dpa | 244.1242955 | 309.2329042 | 276.6785999 | 0.33935974 |
| homeostatic | 9dpa | 239.0626402 | 299.511872 | 269.2872561 | 0.322625894 |
| homeostatic | 9dpa | 245.6822342 | 148.8240571 | 197.2531456 | -0.719766877 |

| | | | | | |
|---|---|---|---|---|---|
| homeostatic | 9dpa | 55.64242057 | 98.78993523 | 77.2161779 | 0.829085425 |
| homeostatic | 9dpa | 100.6823291 | 67.03962424 | 83.86097666 | -0.582625773 |
| homeostatic | 9dpa | 1582.093327 | 1957.605731 | 1769.849529 | 0.307134935 |
| homeostatic | 9dpa | 18.41187738 | 0 | 9.205938692 | -6.733458353 |
| homeostatic | 9dpa | 29.99987078 | 74.07354256 | 52.03670667 | 1.305870148 |
| homeostatic | 9dpa | 148.1970935 | 402.8719849 | 275.5345392 | 1.442526968 |
| homeostatic | 9dpa | 868.4027632 | 790.9537087 | 829.6782359 | -0.136551528 |
| homeostatic | 9dpa | 93.00525019 | 67.72135364 | 80.36330192 | -0.468595646 |
| homeostatic | 9dpa | 18.36705818 | 0 | 9.18352909 | -6.729459865 |
| homeostatic | 9dpa | 0 | 20.214952 | 10.107476 | 6.726296858 |
| homeostatic | 9dpa | 92.14317875 | 72.54685012 | 82.34501444 | -0.346549571 |
| homeostatic | 9dpa | 78.80485038 | 106.2859271 | 92.54538875 | 0.430936645 |
| homeostatic | 9dpa | 16.23280628 | 69.97718113 | 43.10499371 | 2.113806321 |
| homeostatic | 9dpa | 48.78379947 | 215.2411155 | 132.0124575 | 2.141823724 |
| homeostatic | 9dpa | 4.509983497 | 48.02446342 | 26.26722346 | 3.397897676 |
| homeostatic | 9dpa | 135.2716605 | 231.1012539 | 183.1864572 | 0.773563589 |
| homeostatic | 9dpa | 16.85603841 | 59.04327369 | 37.94965605 | 1.809355698 |
| homeostatic | 9dpa | 19.44355583 | 33.33093842 | 26.38724712 | 0.775452224 |
| homeostatic | 9dpa | 18.27567009 | 0 | 9.137835044 | -6.722808169 |
| homeostatic | 9dpa | 324.6564601 | 290.6780229 | 307.6672415 | -0.156899422 |
| homeostatic | 9dpa | 17.42561839 | 44.36835875 | 30.89698857 | 1.335491775 |
| homeostatic | 9dpa | 238.0116727 | 161.6529964 | 199.8323346 | -0.564214415 |
| homeostatic | 9dpa | 0 | 20.08351375 | 10.04175688 | 6.71871669 |
| homeostatic | 9dpa | 0 | 20.08351375 | 10.04175688 | 6.71871669 |
| homeostatic | 9dpa | 18.23909274 | 0 | 9.11954637 | -6.7198232 |
| homeostatic | 9dpa | 90.51842176 | 57.98453272 | 74.25147724 | -0.641774541 |
| homeostatic | 9dpa | 508.5263825 | 418.8608002 | 463.6935914 | -0.281231441 |
| homeostatic | 9dpa | 415.6125586 | 476.9766851 | 446.2946219 | 0.202893113 |
| homeostatic | 9dpa | 18.20567637 | 0 | 9.102838185 | -6.717195147 |
| homeostatic | 9dpa | 41.09277311 | 21.22886757 | 31.16082034 | -0.942029514 |
| homeostatic | 9dpa | 36.86734807 | 62.57000062 | 49.71867434 | 0.752638734 |
| homeostatic | 9dpa | 79.6997705 | 100.6290151 | 90.16439279 | 0.338798437 |
| homeostatic | 9dpa | 33.46447673 | 47.70091955 | 40.58269814 | 0.515594059 |
| homeostatic | 9dpa | 147.7653211 | 122.1116826 | 134.9385019 | -0.283299154 |
| homeostatic | 9dpa | 20.27801026 | 31.67645415 | 25.97723221 | 0.640426019 |
| homeostatic | 9dpa | 119.2821896 | 217.5867358 | 168.4344627 | 0.866478468 |
| homeostatic | 9dpa | 146.3718197 | 117.8206584 | 132.0962391 | -0.317495256 |
| homeostatic | 9dpa | 2539.056299 | 2280.70337 | 2409.879835 | -0.154716083 |
| homeostatic | 9dpa | 245.5855522 | 155.8623142 | 200.7239332 | -0.651811163 |
| homeostatic | 9dpa | 87.47154768 | 150.9523042 | 119.2119259 | 0.789425985 |
| homeostatic | 9dpa | 24.493301 | 37.74712987 | 31.12021544 | 0.623930263 |
| homeostatic | 9dpa | 133.3658886 | 163.1850252 | 148.2754569 | 0.296699868 |
| homeostatic | 9dpa | 0 | 19.97871055 | 9.989355274 | 6.709313823 |
| homeostatic | 9dpa | 145.2037589 | 92.7423075 | 118.9730332 | -0.643333711 |
| homeostatic | 9dpa | 117.6235805 | 160.0529592 | 138.8382699 | 0.437603523 |

| | | | | | |
|---|---|---|---|---|---|
| homeostatic | 9dpa | 279.8721306 | 319.4040984 | 299.6381145 | 0.1972886 |
| homeostatic | 9dpa | 85.47198577 | 38.98203311 | 62.22700944 | -1.134679008 |
| homeostatic | 9dpa | 32.74718882 | 82.71928116 | 57.73323499 | 1.331294619 |
| homeostatic | 9dpa | 4501.128361 | 5171.399781 | 4836.264071 | 0.200462263 |
| homeostatic | 9dpa | 13947.76515 | 16384.09439 | 15165.92977 | 0.232194527 |
| homeostatic | 9dpa | 71.89415705 | 189.3125077 | 130.6033324 | 1.396723157 |
| homeostatic | 9dpa | 40.33005255 | 62.2415471 | 51.28579982 | 0.619285558 |
| homeostatic | 9dpa | 40.57739259 | 169.2396599 | 104.9085262 | 2.059716679 |
| homeostatic | 9dpa | 150.8815025 | 117.699423 | 134.2904628 | -0.356964818 |
| homeostatic | 9dpa | 755.0659434 | 1074.815064 | 914.9405037 | 0.510068407 |
| homeostatic | 9dpa | 285.9579214 | 248.0160202 | 266.9869708 | -0.212510002 |
| homeostatic | 9dpa | 45.24307194 | 178.0196633 | 111.6313676 | 1.976166551 |
| homeostatic | 9dpa | 2868.117974 | 3328.680254 | 3098.399114 | 0.215694836 |
| homeostatic | 9dpa | 579.9634963 | 468.4280426 | 524.1957694 | -0.312593138 |
| homeostatic | 9dpa | 484.6456811 | 307.1539901 | 395.8998356 | -0.660967516 |
| homeostatic | 9dpa | 18.0336971 | 0 | 9.016848549 | -6.70305875 |
| homeostatic | 9dpa | 58.85200233 | 12.55146068 | 35.7017315 | -2.23322131 |
| homeostatic | 9dpa | 211.2585368 | 145.6523455 | 178.4554412 | -0.536642076 |
| homeostatic | 9dpa | 43.17878509 | 24.19804471 | 33.6884149 | -0.842303235 |
| homeostatic | 9dpa | 160.3390498 | 113.9628427 | 137.1509462 | -0.499331545 |
| homeostatic | 9dpa | 0 | 19.8330619 | 9.916530949 | 6.698540241 |
| homeostatic | 9dpa | 91.40661234 | 61.62478329 | 76.51569781 | -0.565568465 |
| homeostatic | 9dpa | 87.46244053 | 145.5408375 | 116.501639 | 0.73332811 |
| homeostatic | 9dpa | 1287.954702 | 1627.767448 | 1457.861075 | 0.337946731 |
| homeostatic | 9dpa | 17.92289351 | 0 | 8.961446754 | -6.694999545 |
| homeostatic | 9dpa | 41.60348816 | 67.32713504 | 54.4653116 | 0.704379475 |
| homeostatic | 9dpa | 6.656023847 | 82.85375253 | 44.75488819 | 3.642139209 |
| homeostatic | 9dpa | 6.656023847 | 82.85375253 | 44.75488819 | 3.642139209 |
| homeostatic | 9dpa | 67.07418262 | 28.33280652 | 47.70349457 | -1.241275842 |
| homeostatic | 9dpa | 0 | 19.72945468 | 9.864727341 | 6.691395621 |
| homeostatic | 9dpa | 58.16219615 | 26.40878868 | 42.28549241 | -1.119779201 |
| homeostatic | 9dpa | 521.8789577 | 442.1929513 | 482.0359545 | -0.242575813 |
| homeostatic | 9dpa | 277.6860317 | 188.5934399 | 233.1397358 | -0.551534842 |
| homeostatic | 9dpa | 539.8370633 | 382.3896726 | 461.1133679 | -0.497041985 |
| homeostatic | 9dpa | 0 | 19.65850653 | 9.829253267 | 6.687178922 |
| homeostatic | 9dpa | 62.64569175 | 17.50421452 | 40.07495313 | -1.834278617 |
| homeostatic | 9dpa | 526.8138271 | 368.8532041 | 447.8335156 | -0.514808863 |
| homeostatic | 9dpa | 575.97886 | 789.9869256 | 682.9828928 | 0.455619412 |
| homeostatic | 9dpa | 41.00606026 | 28.51740604 | 34.76173315 | -0.533111635 |
| homeostatic | 9dpa | 103.0456445 | 50.7480115 | 76.89682801 | -1.032853772 |
| homeostatic | 9dpa | 15.70296373 | 84.19528843 | 49.94912608 | 2.423114768 |
| homeostatic | 9dpa | 0 | 19.60201864 | 9.80100932 | 6.682686964 |
| homeostatic | 9dpa | 0 | 19.60201864 | 9.80100932 | 6.682686964 |
| homeostatic | 9dpa | 150.5872455 | 122.9473013 | 136.7672734 | -0.287327277 |
| homeostatic | 9dpa | 76.41858338 | 55.90312607 | 66.16085473 | -0.446222504 |

| | | | | | |
|---|---|---|---|---|---|
| homeostatic | 9dpa | 112.4899773 | 133.411034 | 122.9505056 | 0.24930346 |
| homeostatic | 9dpa | 72.99600808 | 169.6478746 | 121.3219413 | 1.218594085 |
| homeostatic | 9dpa | 83.7094135 | 61.64086403 | 72.67513877 | -0.433031482 |
| homeostatic | 9dpa | 74.42095041 | 58.41672007 | 66.41883524 | -0.359882723 |
| homeostatic | 9dpa | 1951.602463 | 2145.805688 | 2048.704075 | 0.136826481 |
| homeostatic | 9dpa | 2.858143708 | 28.8155507 | 15.8368472 | 3.332912754 |
| homeostatic | 9dpa | 196.3816805 | 236.9183311 | 216.6500058 | 0.273785928 |
| homeostatic | 9dpa | 308.3291639 | 217.5959405 | 262.9625522 | -0.499877296 |
| homeostatic | 9dpa | 14453.50871 | 15890.70918 | 15172.10894 | 0.136715182 |
| homeostatic | 9dpa | 43.69677725 | 26.50270145 | 35.09973935 | -0.735150189 |
| homeostatic | 9dpa | 58.93874097 | 42.86043224 | 50.8995866 | -0.467568392 |
| homeostatic | 9dpa | 95.1366333 | 121.6496716 | 108.3931525 | 0.353755441 |
| homeostatic | 9dpa | 77.4692558 | 55.01661071 | 66.24293326 | -0.499475736 |
| homeostatic | 9dpa | 44.90665449 | 7.742668729 | 26.32466161 | -2.526548106 |
| homeostatic | 9dpa | 338.2608208 | 254.8950126 | 296.5779167 | -0.40265311 |
| homeostatic | 9dpa | 39.04206955 | 139.9556628 | 89.49886616 | 1.840232691 |
| homeostatic | 9dpa | 1068.236362 | 1334.717884 | 1201.477123 | 0.321853184 |
| homeostatic | 9dpa | 86.8415248 | 165.5415979 | 126.1915613 | 0.933763132 |
| homeostatic | 9dpa | 0 | 19.43687089 | 9.718435446 | 6.669621503 |
| homeostatic | 9dpa | 64.24103986 | 40.59758305 | 52.41931145 | -0.652131601 |
| homeostatic | 9dpa | 2858.259743 | 3296.477307 | 3077.368525 | 0.205521878 |
| homeostatic | 9dpa | 28.11169763 | 14.91651074 | 21.51410418 | -0.923874484 |
| homeostatic | 9dpa | 159.4522183 | 64.10415015 | 111.7781842 | -1.318468739 |
| homeostatic | 9dpa | 1761.233122 | 1580.520132 | 1670.876627 | -0.156533409 |
| homeostatic | 9dpa | 87.63739168 | 66.35662419 | 76.99700793 | -0.409399561 |
| homeostatic | 9dpa | 58.67440026 | 151.9980473 | 105.3362238 | 1.375218509 |
| homeostatic | 9dpa | 1939.652189 | 2208.047299 | 2073.849744 | 0.187865104 |
| homeostatic | 9dpa | 127.9205979 | 196.6054937 | 162.2630458 | 0.625706409 |
| homeostatic | 9dpa | 41.69388661 | 22.1659829 | 31.92993475 | -0.90201392 |
| homeostatic | 9dpa | 55.24824387 | 21.58489588 | 38.41656987 | -1.366749947 |
| homeostatic | 9dpa | 59.98456959 | 43.06905094 | 51.52681027 | -0.475855861 |
| homeostatic | 9dpa | 169.3474301 | 137.3057842 | 153.3266072 | -0.309281364 |
| homeostatic | 9dpa | 99.68839358 | 39.9090709 | 69.79873224 | -1.312844726 |
| homeostatic | 9dpa | 22.31956922 | 39.93089685 | 31.12523304 | 0.836248336 |
| homeostatic | 9dpa | 48.84546161 | 92.04147081 | 70.44346621 | 0.917835511 |
| homeostatic | 9dpa | 17.51403461 | 0 | 8.757017303 | -6.66085741 |
| homeostatic | 9dpa | 41.29756684 | 26.26493964 | 33.78125324 | -0.642571128 |
| homeostatic | 9dpa | 43.96479512 | 15.93624295 | 29.95051903 | -1.472940491 |
| homeostatic | 9dpa | 0 | 19.27365467 | 9.636827336 | 6.657228708 |
| homeostatic | 9dpa | 68.85593723 | 40.32861545 | 54.59227634 | -0.762655801 |
| homeostatic | 9dpa | 4.876347075 | 23.61727765 | 14.24681236 | 2.268748882 |
| homeostatic | 9dpa | 234.7316548 | 161.5775959 | 198.1546254 | -0.540957316 |
| homeostatic | 9dpa | 35.45879506 | 55.90942365 | 45.68410935 | 0.648652463 |
| homeostatic | 9dpa | 45.89678487 | 69.3042821 | 57.60053348 | 0.588064866 |
| homeostatic | 9dpa | 223.1106718 | 260.1957778 | 241.6532248 | 0.223227622 |

| | | | | | |
|---|---|---|---|---|---|
| homeostatic | 9dpa | 0 | 19.20062944 | 9.600314721 | 6.651952918 |
| homeostatic | 9dpa | 18282.47545 | 25153.71718 | 21718.09632 | 0.460280084 |
| homeostatic | 9dpa | 236.8013604 | 170.5630879 | 203.6822242 | -0.471691926 |
| homeostatic | 9dpa | 284.2371067 | 230.0432947 | 257.1402007 | -0.306834867 |
| homeostatic | 9dpa | 121.6712812 | 92.70180202 | 107.1865416 | -0.38369705 |
| homeostatic | 9dpa | 1225.914649 | 1476.678067 | 1351.296358 | 0.267671237 |
| homeostatic | 9dpa | 220.4894349 | 144.8669826 | 182.6782087 | -0.609866788 |
| homeostatic | 9dpa | 85.97038187 | 49.70331942 | 67.83685065 | -0.796209101 |
| homeostatic | 9dpa | 271.3150316 | 197.728415 | 234.5217233 | -0.460713585 |
| homeostatic | 9dpa | 54.38689861 | 36.10531587 | 45.24610724 | -0.609177758 |
| homeostatic | 9dpa | 291.260974 | 251.0121245 | 271.1365493 | -0.208683313 |
| homeostatic | 9dpa | 34.59806567 | 80.72395998 | 57.66101283 | 1.224131115 |
| homeostatic | 9dpa | 2354.018355 | 1870.718235 | 2112.368295 | -0.330838986 |
| homeostatic | 9dpa | 220.6904255 | 180.4537766 | 200.572101 | -0.296110982 |
| homeostatic | 9dpa | 137.1723386 | 111.9821501 | 124.5772443 | -0.293672973 |
| homeostatic | 9dpa | 57.06638656 | 116.4901538 | 86.77827016 | 1.031850335 |
| homeostatic | 9dpa | 189.3135759 | 221.9640579 | 205.6388169 | 0.23823454 |
| homeostatic | 9dpa | 36.28305655 | 5.824320261 | 21.0536884 | -2.629393011 |
| homeostatic | 9dpa | 382.7929205 | 206.191783 | 294.4923517 | -0.894609152 |
| homeostatic | 9dpa | 0 | 19.02358743 | 9.511793713 | 6.640900344 |
| homeostatic | 9dpa | 17.26590273 | 0 | 8.632951365 | -6.641223011 |
| homeostatic | 9dpa | 130.4981352 | 177.4271469 | 153.962641 | 0.445897909 |
| homeostatic | 9dpa | 5435.931652 | 5938.332567 | 5687.132109 | 0.128148228 |
| homeostatic | 9dpa | 351.9267799 | 431.0502363 | 391.4885081 | 0.295615975 |
| homeostatic | 9dpa | 1034.517499 | 909.1451039 | 971.8313014 | -0.185466465 |
| homeostatic | 9dpa | 118.0611382 | 53.326491 | 85.6938146 | -1.141391248 |
| homeostatic | 9dpa | 123.2603159 | 33.65374958 | 78.45703274 | -1.871045138 |
| homeostatic | 9dpa | 123.2603159 | 33.65374958 | 78.45703274 | -1.871045138 |
| homeostatic | 9dpa | 139.3167214 | 93.76878839 | 116.5427549 | -0.581104452 |
| homeostatic | 9dpa | 11417.11441 | 8134.662756 | 9775.888584 | -0.489142228 |
| homeostatic | 9dpa | 4.593491569 | 31.71045566 | 18.15197361 | 2.787783613 |
| homeostatic | 9dpa | 17.21743844 | 0 | 8.608719221 | -6.636225471 |
| homeostatic | 9dpa | 17.21743844 | 0 | 8.608719221 | -6.636225471 |
| homeostatic | 9dpa | 51.67673793 | 72.25029767 | 61.9635178 | 0.49149404 |
| homeostatic | 9dpa | 43.5012743 | 74.91482989 | 59.2080521 | 0.780033563 |
| homeostatic | 9dpa | 3369.305465 | 2981.58865 | 3175.447058 | -0.176878654 |
| homeostatic | 9dpa | 78.34894719 | 53.63735994 | 65.99315357 | -0.531231418 |
| homeostatic | 9dpa | 14.03384523 | 44.060464 | 29.04715462 | 1.639034659 |
| homeostatic | 9dpa | 37.78306682 | 26.80787756 | 32.29547219 | -0.517353269 |
| homeostatic | 9dpa | 1244.756844 | 1453.929567 | 1349.343205 | 0.224210508 |
| homeostatic | 9dpa | 252.501324 | 81.42105161 | 166.9611878 | -1.633840998 |
| homeostatic | 9dpa | 32.6176088 | 19.66072172 | 26.13916526 | -0.740907122 |
| homeostatic | 9dpa | 116.475225 | 60.13857492 | 88.30689998 | -0.946499291 |
| homeostatic | 9dpa | 479.8277886 | 535.3609265 | 507.5943575 | 0.158443648 |
| homeostatic | 9dpa | 0 | 18.89503123 | 9.447515617 | 6.628804976 |

| | | | | | |
|---|---|---|---|---|---|
| homeostatic | 9dpa | 0 | 18.89503123 | 9.447515617 | 6.628804976 |
| homeostatic | 9dpa | 528.1159044 | 980.1322184 | 754.1240614 | 0.891490285 |
| homeostatic | 9dpa | 115.6427785 | 146.3867263 | 131.0147524 | 0.330718361 |
| homeostatic | 9dpa | 245.9037534 | 350.5994238 | 298.2515886 | 0.513923349 |
| homeostatic | 9dpa | 37.86636719 | 14.36043831 | 26.11340275 | -1.416256257 |
| homeostatic | 9dpa | 588.4342866 | 731.2571795 | 659.8457331 | 0.31337204 |
| homeostatic | 9dpa | 216.1227026 | 143.828977 | 179.9758398 | -0.586187832 |
| homeostatic | 9dpa | 862.100733 | 1108.18437 | 985.1425515 | 0.362851995 |
| homeostatic | 9dpa | 33.92085596 | 16.48907083 | 25.20496339 | -1.037828925 |
| homeostatic | 9dpa | 246.1616036 | 154.8601869 | 200.5108953 | -0.66706602 |
| homeostatic | 9dpa | 345.4298727 | 383.1786594 | 364.3042661 | 0.148840115 |
| homeostatic | 9dpa | 38.95483385 | 11.34114568 | 25.14798977 | -1.788095084 |
| homeostatic | 9dpa | 116.79659 | 318.4895567 | 217.6430734 | 1.446752448 |
| homeostatic | 9dpa | 295.4137559 | 338.8455044 | 317.1296301 | 0.19549473 |
| homeostatic | 9dpa | 183.0208439 | 217.1703694 | 200.0956067 | 0.244079714 |
| homeostatic | 9dpa | 188.3017241 | 312.8782106 | 250.5899674 | 0.729579637 |
| homeostatic | 9dpa | 100.5964556 | 121.8920724 | 111.244264 | 0.273932354 |
| homeostatic | 9dpa | 273.242979 | 230.5904249 | 251.9167019 | -0.243101049 |
| homeostatic | 9dpa | 67.11973583 | 36.4463873 | 51.78306156 | -0.897168541 |
| homeostatic | 9dpa | 143.4807718 | 74.71320893 | 109.0969904 | -0.939601861 |
| homeostatic | 9dpa | 288.1661314 | 233.9389456 | 261.0525385 | -0.304366543 |
| homeostatic | 9dpa | 43.03203815 | 86.19672265 | 64.6143804 | 1.004285755 |
| homeostatic | 9dpa | 108.3194146 | 150.2482145 | 129.2838146 | 0.47485527 |
| homeostatic | 9dpa | 157.8211332 | 197.6364648 | 177.728799 | 0.33363452 |
| homeostatic | 9dpa | 32.48818067 | 134.4713312 | 83.47975594 | 2.04863193 |
| homeostatic | 9dpa | 223.710057 | 273.3574388 | 248.5337479 | 0.286211885 |
| homeostatic | 9dpa | 61.63604037 | 89.75106737 | 75.69355387 | 0.534911568 |
| homeostatic | 9dpa | 20.05068734 | 76.45014345 | 48.2504154 | 1.932382776 |
| homeostatic | 9dpa | 16.98656474 | 0 | 8.493282369 | -6.617604844 |
| homeostatic | 9dpa | 258.7182394 | 192.0735883 | 225.3959138 | -0.433925776 |
| homeostatic | 9dpa | 0 | 18.71424745 | 9.357123724 | 6.614699796 |
| homeostatic | 9dpa | 47.31014245 | 216.8176938 | 132.0639181 | 2.19668108 |
| homeostatic | 9dpa | 101.3043014 | 61.72905042 | 81.5166759 | -0.714084092 |
| homeostatic | 9dpa | 67.56774999 | 26.77283874 | 47.17029437 | -1.342103997 |
| homeostatic | 9dpa | 36.66526271 | 22.76311035 | 29.71418653 | -0.702528923 |
| homeostatic | 9dpa | 594.0614326 | 522.4016865 | 558.2315595 | -0.181441994 |
| homeostatic | 9dpa | 852.5284638 | 632.8234127 | 742.6759383 | -0.431417576 |
| homeostatic | 9dpa | 294.6272993 | 373.3907756 | 334.0090374 | 0.336413105 |
| homeostatic | 9dpa | 0 | 18.65878979 | 9.329394893 | 6.610625891 |
| homeostatic | 9dpa | 50.62777893 | 19.91416777 | 35.27097335 | -1.333503711 |
| homeostatic | 9dpa | 127.2050382 | 96.39794369 | 111.8014909 | -0.392988289 |
| homeostatic | 9dpa | 1438.349647 | 1683.799511 | 1561.074579 | 0.226438331 |
| homeostatic | 9dpa | 1258.909993 | 1491.157177 | 1375.033585 | 0.243446512 |
| homeostatic | 9dpa | 257.6614057 | 291.7724587 | 274.7169322 | 0.17809479 |
| homeostatic | 9dpa | 967.2478694 | 795.2263493 | 881.2371094 | -0.281692734 |

| | | | | | |
|---|---|---|---|---|---|
| homeostatic | 9dpa | 0 | 18.60435014 | 9.30217507 | 6.607325141 |
| homeostatic | 9dpa | 47.18915429 | 100.628328 | 73.90874116 | 1.09083159 |
| homeostatic | 9dpa | 44.95432712 | 315.5084888 | 180.2314079 | 2.811805224 |
| homeostatic | 9dpa | 48.66867252 | 24.60357331 | 36.63612291 | -0.985018236 |
| homeostatic | 9dpa | 3150.084678 | 3666.909226 | 3408.496952 | 0.219865817 |
| homeostatic | 9dpa | 206.2638253 | 145.1821186 | 175.7229719 | -0.503857418 |
| homeostatic | 9dpa | 3699.647501 | 3055.24301 | 3377.445255 | -0.276468505 |
| homeostatic | 9dpa | 768.0399957 | 666.7364166 | 717.3882061 | -0.204493324 |
| homeostatic | 9dpa | 209.1985502 | 118.7248939 | 163.9617221 | -0.813609851 |
| homeostatic | 9dpa | 194.5593352 | 233.3867073 | 213.9730213 | 0.266391069 |
| homeostatic | 9dpa | 139.7714512 | 109.9459785 | 124.8587149 | -0.336179398 |
| homeostatic | 9dpa | 29.641403 | 51.59422548 | 40.61781424 | 0.797524424 |
| homeostatic | 9dpa | 57.33885802 | 81.0542937 | 69.19657586 | 0.509739879 |
| homeostatic | 9dpa | 223.3880155 | 170.7415998 | 197.0648077 | -0.380780482 |
| homeostatic | 9dpa | 86.49472772 | 65.53145431 | 76.01309102 | -0.405552895 |
| homeostatic | 9dpa | 138.6647711 | 178.5803101 | 158.6225406 | 0.357213154 |
| homeostatic | 9dpa | 18794.95832 | 20836.94336 | 19815.95084 | 0.148956212 |
| homeostatic | 9dpa | 132.1444277 | 62.24814145 | 97.19628458 | -1.085164357 |
| homeostatic | 9dpa | 16.76106556 | 0 | 8.380532781 | -6.598323727 |
| homeostatic | 9dpa | 1033.120841 | 806.3804244 | 919.7506325 | -0.357764622 |
| homeostatic | 9dpa | 130.7933996 | 78.21728129 | 104.5053404 | -0.741301068 |
| homeostatic | 9dpa | 149.7148132 | 103.8017159 | 126.7582645 | -0.534737826 |
| homeostatic | 9dpa | 162.0577138 | 119.2081533 | 140.6329335 | -0.44240717 |
| homeostatic | 9dpa | 573.1392388 | 491.1178832 | 532.128561 | -0.226401284 |
| homeostatic | 9dpa | 35.29775224 | 53.53305634 | 44.41540429 | 0.588165139 |
| homeostatic | 9dpa | 44.05872533 | 28.9235289 | 36.49112711 | -0.631674982 |
| homeostatic | 9dpa | 58.50934846 | 17.22353246 | 37.86644046 | -1.753747736 |
| homeostatic | 9dpa | 345.9536507 | 180.3716095 | 263.1626301 | -0.937322309 |
| homeostatic | 9dpa | 49.11441845 | 32.76198143 | 40.93819994 | -0.60122151 |
| homeostatic | 9dpa | 324.8735431 | 593.6233074 | 459.2484253 | 0.869913066 |
| homeostatic | 9dpa | 115.4000964 | 43.42323876 | 79.41166759 | -1.413673282 |
| homeostatic | 9dpa | 91.70794815 | 66.59875016 | 79.15334916 | -0.474770042 |
| homeostatic | 9dpa | 66.2593439 | 44.02873044 | 55.14403717 | -0.569823721 |
| homeostatic | 9dpa | 38.78760953 | 52.74749679 | 45.76755316 | 0.447775321 |
| homeostatic | 9dpa | 80.12747672 | 51.56350499 | 65.84549085 | -0.627600961 |
| homeostatic | 9dpa | 31.83383415 | 122.8682095 | 77.35102184 | 1.951057805 |
| homeostatic | 9dpa | 0 | 18.36810869 | 9.184054345 | 6.588883147 |
| homeostatic | 9dpa | 30.07340303 | 18.94561931 | 24.50951117 | -0.671212933 |
| homeostatic | 9dpa | 123.5209751 | 174.2463778 | 148.8836764 | 0.499482152 |
| homeostatic | 9dpa | 108.492932 | 133.5985775 | 121.0457548 | 0.301944154 |
| homeostatic | 9dpa | 40.00736869 | 405.6682688 | 222.8378188 | 3.342209082 |
| homeostatic | 9dpa | 643.9400598 | 754.4716768 | 699.2058683 | 0.226335672 |
| homeostatic | 9dpa | 23.63624473 | 44.13127734 | 33.88376103 | 0.910165204 |
| homeostatic | 9dpa | 34.75991257 | 21.71064546 | 28.23527902 | -0.673106102 |
| homeostatic | 9dpa | 113.3823056 | 71.79919184 | 92.59074874 | -0.652537215 |

| | | | | | |
| --- | --- | --- | --- | --- | --- |
| homeostatic | 9dpa | 137.9973538 | 111.9481597 | 124.9727568 | -0.302024187 |
| homeostatic | 9dpa | 0 | 18.2864462 | 9.143223102 | 6.583927482 |
| homeostatic | 9dpa | 1766.521101 | 2347.045893 | 2056.783497 | 0.409446554 |
| homeostatic | 9dpa | 382.0382522 | 260.3218309 | 321.1800416 | -0.553493823 |
| homeostatic | 9dpa | 60.03916127 | 79.61493423 | 69.82704775 | 0.412398134 |
| homeostatic | 9dpa | 307.5530278 | 350.4321487 | 328.9925882 | 0.183590901 |
| homeostatic | 9dpa | 4570.621226 | 4302.621303 | 4436.621264 | -0.086975918 |
| homeostatic | 9dpa | 78.64298641 | 102.7015491 | 90.67226777 | 0.392611112 |
| homeostatic | 9dpa | 158.05951 | 263.9614642 | 211.0104871 | 0.737861202 |
| homeostatic | 9dpa | 127.8109591 | 103.9838204 | 115.8973898 | -0.294941884 |
| homeostatic | 9dpa | 16.50123432 | 0 | 8.250617158 | -6.57580126 |
| homeostatic | 9dpa | 48.22250942 | 20.97394729 | 34.59822836 | -1.209550779 |
| homeostatic | 9dpa | 852.5602369 | 715.2032484 | 783.8817427 | -0.254052031 |
| homeostatic | 9dpa | 298.6941597 | 249.5223535 | 274.1082566 | -0.262993119 |
| homeostatic | 9dpa | 105.5507064 | 72.11625669 | 88.83348155 | -0.545973022 |
| homeostatic | 9dpa | 485.6541115 | 444.8607905 | 465.257451 | -0.127329456 |
| homeostatic | 9dpa | 0 | 18.15332056 | 9.076660279 | 6.573005309 |
| homeostatic | 9dpa | 86.40885116 | 161.8458537 | 124.1273524 | 0.907884163 |
| homeostatic | 9dpa | 87.10351973 | 120.1654506 | 103.6344851 | 0.453141541 |
| homeostatic | 9dpa | 221.8146838 | 168.5492987 | 195.1819913 | -0.402758866 |
| homeostatic | 9dpa | 86.57097735 | 55.66744706 | 71.1192122 | -0.642470099 |
| homeostatic | 9dpa | 31.18431482 | 19.45821048 | 25.32126265 | -0.697286546 |
| homeostatic | 9dpa | 0 | 18.13186724 | 9.065933621 | 6.570202265 |
| homeostatic | 9dpa | 26.76061589 | 104.780774 | 65.77069493 | 1.971477203 |
| homeostatic | 9dpa | 29.29648154 | 81.32637486 | 55.3114282 | 1.476294795 |
| homeostatic | 9dpa | 101.9881748 | 122.3373421 | 112.1627584 | 0.272389941 |
| homeostatic | 9dpa | 86.90414474 | 174.0985289 | 130.5013368 | 1.000458721 |
| homeostatic | 9dpa | 0 | 18.11695013 | 9.058475064 | 6.568080233 |
| homeostatic | 9dpa | 593.2552841 | 1098.918069 | 846.0866765 | 0.890117796 |
| homeostatic | 9dpa | 0 | 18.10305103 | 9.051525515 | 6.566779424 |
| homeostatic | 9dpa | 78.14499564 | 118.211126 | 98.17806081 | 0.598545199 |
| homeostatic | 9dpa | 284.9868224 | 335.9340306 | 310.4604265 | 0.235612314 |
| homeostatic | 9dpa | 128.1169381 | 75.80151299 | 101.9592255 | -0.761071441 |
| homeostatic | 9dpa | 53.14733304 | 72.12049058 | 62.63391181 | 0.435729608 |
| homeostatic | 9dpa | 91.87300355 | 62.77649027 | 77.32474691 | -0.55057039 |
| homeostatic | 9dpa | 440.8928522 | 276.8113725 | 358.8521123 | -0.671665586 |
| homeostatic | 9dpa | 156.0154837 | 184.868014 | 170.4417489 | 0.249042925 |
| homeostatic | 9dpa | 35.15547184 | 83.84862425 | 59.50204804 | 1.248196064 |
| homeostatic | 9dpa | 182.9509769 | 118.4545516 | 150.7027643 | -0.622833339 |
| homeostatic | 9dpa | 170.214907 | 244.577182 | 207.3960445 | 0.523228305 |
| homeostatic | 9dpa | 178.2077508 | 130.0730595 | 154.1404051 | -0.452900336 |
| homeostatic | 9dpa | 41.07314556 | 23.87662406 | 32.47488481 | -0.789351036 |
| homeostatic | 9dpa | 89.00921697 | 61.31594195 | 75.16257946 | -0.549540636 |
| homeostatic | 9dpa | 77.48861831 | 56.73932789 | 67.1139731 | -0.458515254 |
| homeostatic | 9dpa | 44.17979216 | 17.56924942 | 30.87452079 | -1.323265973 |

| | | | | | |
|---|---|---|---|---|---|
| homeostatic | 9dpa | 126.8319484 | 94.01686691 | 110.4244077 | -0.431819582 |
| homeostatic | 9dpa | 428.9105087 | 356.3092252 | 392.609867 | -0.271275918 |
| homeostatic | 9dpa | 181.9818284 | 254.3685075 | 218.175168 | 0.48062436 |
| homeostatic | 9dpa | 110.9687435 | 78.50172506 | 94.73523429 | -0.503388435 |
| homeostatic | 9dpa | 35.5166103 | 77.86839051 | 56.69250041 | 1.130855538 |
| homeostatic | 9dpa | 439.5707006 | 356.9236135 | 398.2471571 | -0.297305443 |
| homeostatic | 9dpa | 518.5372842 | 369.6743916 | 444.1058379 | -0.487528913 |
| homeostatic | 9dpa | 129.7370955 | 176.6918573 | 153.2144764 | 0.445086059 |
| homeostatic | 9dpa | 311.3863643 | 258.133769 | 284.7600666 | -0.274730641 |
| homeostatic | 9dpa | 52.10973395 | 124.2743053 | 88.19201963 | 1.25590477 |
| homeostatic | 9dpa | 18.47688131 | 32.95878242 | 25.71783186 | 0.818720823 |
| homeostatic | 9dpa | 52.74440306 | 33.44672661 | 43.09556484 | -0.658974915 |
| homeostatic | 9dpa | 335.3702122 | 386.4031684 | 360.8866903 | 0.204260511 |
| homeostatic | 9dpa | 16.24140307 | 0 | 8.120701535 | -6.552921873 |
| homeostatic | 9dpa | 1142.160724 | 916.093775 | 1029.12725 | -0.315779345 |
| homeostatic | 9dpa | 34.96602234 | 3.339331831 | 19.15267709 | -3.347014822 |
| homeostatic | 9dpa | 151.0916115 | 122.6466027 | 136.8691071 | -0.301725613 |
| homeostatic | 9dpa | 32.04974948 | 20.59779956 | 26.32377452 | -0.623351947 |
| homeostatic | 9dpa | 8.469692819 | 33.64048292 | 21.05508787 | 1.982853771 |
| homeostatic | 9dpa | 0 | 17.84924201 | 8.924621007 | 6.546379166 |
| homeostatic | 9dpa | 67.90202855 | 94.05925755 | 80.98064305 | 0.461998642 |
| homeostatic | 9dpa | 57.42242238 | 15.87443252 | 36.64842745 | -1.846440312 |
| homeostatic | 9dpa | 140.7302586 | 77.5001431 | 109.1152009 | -0.868810374 |
| homeostatic | 9dpa | 3.377806201 | 31.68701121 | 17.53240871 | 3.22883002 |
| homeostatic | 9dpa | 84.09145924 | 320.6733118 | 202.3823855 | 1.931292113 |
| homeostatic | 9dpa | 162.9157416 | 226.2837321 | 194.5997368 | 0.47163022 |
| homeostatic | 9dpa | 106.8204001 | 127.5416998 | 117.18105 | 0.261615162 |
| homeostatic | 9dpa | 139.0008749 | 114.6817027 | 126.8412888 | -0.28383993 |
| homeostatic | 9dpa | 20.47909303 | 36.19328215 | 28.33618759 | 0.827657428 |
| homeostatic | 9dpa | 481.0355933 | 609.235418 | 545.1355057 | 0.343417281 |
| homeostatic | 9dpa | 223.6937478 | 159.6488228 | 191.6712853 | -0.487099731 |
| homeostatic | 9dpa | 50.20437222 | 28.94559261 | 39.57498242 | -0.811383532 |
| homeostatic | 9dpa | 0 | 17.81135192 | 8.90567596 | 6.543535997 |
| homeostatic | 9dpa | 192.5725131 | 231.9526963 | 212.2626047 | 0.265275282 |
| homeostatic | 9dpa | 0 | 17.79022038 | 8.895110192 | 6.542799574 |
| homeostatic | 9dpa | 90.93789886 | 63.61446281 | 77.27618083 | -0.511899932 |
| homeostatic | 9dpa | 48.82054401 | 31.8205629 | 40.32055346 | -0.621495029 |
| homeostatic | 9dpa | 1607.219194 | 1276.755166 | 1441.98718 | -0.333441996 |
| homeostatic | 9dpa | 34.19700342 | 16.39485281 | 25.29592811 | -1.06485392 |
| homeostatic | 9dpa | 115.1096482 | 153.4053967 | 134.2575225 | 0.415164615 |
| homeostatic | 9dpa | 58.60860851 | 43.32594905 | 50.96727878 | -0.449338236 |
| homeostatic | 9dpa | 168.2938097 | 120.018021 | 144.1559153 | -0.495870836 |
| homeostatic | 9dpa | 51.86271083 | 34.08763804 | 42.97517444 | -0.587631687 |
| homeostatic | 9dpa | 4657.729652 | 5231.311971 | 4944.520812 | 0.167108033 |
| homeostatic | 9dpa | 148.1222192 | 181.856869 | 164.9895441 | 0.293025771 |

| | | | | | |
|---|---|---|---|---|---|
| homeostatic | 9dpa | 40.28038867 | 79.95650707 | 60.11844787 | 0.990762044 |
| homeostatic | 9dpa | 33006.36485 | 38035.56154 | 35520.9632 | 0.2046638 |
| homeostatic | 9dpa | 463.1546768 | 411.0812518 | 437.1179643 | -0.177472653 |
| homeostatic | 9dpa | 1982.655469 | 2219.98157 | 2101.318519 | 0.164482322 |
| homeostatic | 9dpa | 95.57587871 | 154.1363344 | 124.8561065 | 0.692847672 |
| homeostatic | 9dpa | 3011.365624 | 2239.877029 | 2625.621327 | -0.426839924 |
| homeostatic | 9dpa | 675.1037984 | 588.9153951 | 632.0095967 | -0.194992708 |
| homeostatic | 9dpa | 369.1029535 | 240.8065711 | 304.9547623 | -0.613727582 |
| homeostatic | 9dpa | 737.9184719 | 615.8919632 | 676.9052175 | -0.264096195 |
| homeostatic | 9dpa | 945.5882576 | 1103.446922 | 1024.51759 | 0.223742001 |
| homeostatic | 9dpa | 20.14406202 | 83.28416579 | 51.7141139 | 2.048828545 |
| homeostatic | 9dpa | 355.8276158 | 429.4006412 | 392.6141285 | 0.27400178 |
| homeostatic | 9dpa | 655.177552 | 839.1353272 | 747.1564396 | 0.358931715 |
| homeostatic | 9dpa | 33.82885766 | 52.63758618 | 43.23322192 | 0.630441903 |
| homeostatic | 9dpa | 295.2938594 | 397.3922421 | 346.3430508 | 0.429657276 |
| homeostatic | 9dpa | 0 | 17.595433 | 8.797716498 | 6.525685944 |
| homeostatic | 9dpa | 30.15664323 | 46.87562335 | 38.51613329 | 0.640188619 |
| homeostatic | 9dpa | 1215.534733 | 823.5391482 | 1019.53694 | -0.561186302 |
| homeostatic | 9dpa | 197.5926001 | 126.2681508 | 161.9303755 | -0.646389585 |
| homeostatic | 9dpa | 1210.697727 | 1413.691736 | 1312.194731 | 0.22407475 |
| homeostatic | 9dpa | 317.264466 | 393.4953682 | 355.3799171 | 0.315971211 |
| homeostatic | 9dpa | 271.2658794 | 337.4091191 | 304.3374992 | 0.314141331 |
| homeostatic | 9dpa | 2084.386114 | 2228.870707 | 2156.62841 | 0.097476622 |
| homeostatic | 9dpa | 49.74333741 | 31.05404333 | 40.39869037 | -0.671537912 |
| homeostatic | 9dpa | 69.39345515 | 93.13100353 | 81.26222934 | 0.434615613 |
| homeostatic | 9dpa | 37.24730765 | 59.39697039 | 48.32213902 | 0.673221506 |
| homeostatic | 9dpa | 590.4252307 | 784.1745619 | 687.2998963 | 0.407869047 |
| homeostatic | 9dpa | 103.8924885 | 164.4094437 | 134.1509661 | 0.660108434 |
| homeostatic | 9dpa | 162.7749874 | 91.50900852 | 127.141998 | -0.832118146 |
| homeostatic | 9dpa | 67.1054423 | 21.00284722 | 44.05414476 | -1.671753187 |
| homeostatic | 9dpa | 41.42059619 | 141.9889184 | 91.7047573 | 1.778298942 |
| homeostatic | 9dpa | 25.30628947 | 47.58925335 | 36.44777141 | 0.897397529 |
| homeostatic | 9dpa | 248.2375292 | 200.440409 | 224.3389691 | -0.316973061 |
| homeostatic | 9dpa | 42.85968227 | 29.67822722 | 36.26895474 | -0.542364924 |
| homeostatic | 9dpa | 116.7823679 | 30.60773283 | 73.69505037 | -1.924194905 |
| homeostatic | 9dpa | 37.39985323 | 24.15458904 | 30.77722114 | -0.616861589 |
| homeostatic | 9dpa | 620.6600426 | 710.7217177 | 665.6908802 | 0.194383529 |
| homeostatic | 9dpa | 4625.412845 | 4030.031497 | 4327.722171 | -0.199216376 |
| homeostatic | 9dpa | 765.094566 | 636.7481618 | 700.9213639 | -0.264426108 |
| homeostatic | 9dpa | 377.1923166 | 450.6844284 | 413.9383725 | 0.254971318 |
| homeostatic | 9dpa | 248.2244341 | 292.9506773 | 270.5875557 | 0.232474598 |
| homeostatic | 9dpa | 337.2583851 | 517.6381753 | 427.4482802 | 0.617083726 |
| homeostatic | 9dpa | 60.07159959 | 29.1826303 | 44.62711495 | -1.045008629 |
| homeostatic | 9dpa | 72.67458362 | 101.0730331 | 86.87380838 | 0.475097258 |
| homeostatic | 9dpa | 971.5013718 | 872.0448717 | 921.7731218 | -0.158781856 |

| | | | | | |
|---|---|---|---|---|---|
| homeostatic | 9dpa | 108.2580247 | 145.699443 | 126.9787339 | 0.427647889 |
| homeostatic | 9dpa | 152.0495787 | 112.4521591 | 132.2508689 | -0.441433337 |
| homeostatic | 9dpa | 114.2327462 | 59.9782887 | 87.10551747 | -0.923927731 |
| homeostatic | 9dpa | 114.2327462 | 59.9782887 | 87.10551747 | -0.923927731 |
| homeostatic | 9dpa | 114.2327462 | 59.9782887 | 87.10551747 | -0.923927731 |
| homeostatic | 9dpa | 114.2327462 | 59.9782887 | 87.10551747 | -0.923927731 |
| homeostatic | 9dpa | 100.9303772 | 190.183565 | 145.5569711 | 0.909893114 |
| homeostatic | 9dpa | 751.4853817 | 1017.340608 | 884.4129947 | 0.436904848 |
| homeostatic | 9dpa | 42289.39441 | 46500.66369 | 44395.02905 | 0.136934966 |
| homeostatic | 9dpa | 428.5332575 | 338.1437116 | 383.3384846 | -0.337780651 |
| homeostatic | 9dpa | 516.3979035 | 835.6642942 | 676.0310989 | 0.694866191 |
| homeostatic | 9dpa | 51.03243882 | 21.29468966 | 36.16356424 | -1.260440614 |
| homeostatic | 9dpa | 41.95099613 | 57.64568483 | 49.79834048 | 0.456167839 |
| homeostatic | 9dpa | 64.81174026 | 160.9567528 | 112.8842465 | 1.308397061 |
| homeostatic | 9dpa | 564.030176 | 676.9955725 | 620.5128742 | 0.267193094 |
| homeostatic | 9dpa | 46.884067 | 63.0142102 | 54.9491386 | 0.438544973 |
| homeostatic | 9dpa | 408.9835588 | 1122.471362 | 765.7274602 | 1.456530333 |
| homeostatic | 9dpa | 32.71226143 | 46.93287709 | 39.82256926 | 0.509579087 |
| homeostatic | 9dpa | 125.8248656 | 82.40181627 | 104.1133409 | -0.609469077 |
| homeostatic | 9dpa | 226.1190522 | 305.1519076 | 265.6354799 | 0.432591598 |
| homeostatic | 9dpa | 174.3516317 | 125.1560964 | 149.7538641 | -0.47323056 |
| homeostatic | 9dpa | 74.05458683 | 56.90622517 | 65.480406 | -0.393541658 |
| homeostatic | 9dpa | 25.57842718 | 52.18583532 | 38.88213125 | 1.027639427 |
| homeostatic | 9dpa | 101.4344925 | 129.1501927 | 115.2923426 | 0.342972915 |
| homeostatic | 9dpa | 0 | 17.15176631 | 8.575883155 | 6.490024599 |
| homeostatic | 9dpa | 89.96446441 | 55.68827147 | 72.82636794 | -0.701589847 |
| homeostatic | 9dpa | 68.5721533 | 33.90988451 | 51.2410189 | -1.02229821 |
| homeostatic | 9dpa | 198.8915442 | 122.3531275 | 160.6223358 | -0.698857543 |
| homeostatic | 9dpa | 1267.303519 | 1783.715061 | 1525.50929 | 0.493958918 |
| homeostatic | 9dpa | 553.4316448 | 626.7958842 | 590.1137645 | 0.180940092 |
| homeostatic | 9dpa | 239.5262171 | 291.5943055 | 265.5602613 | 0.288685596 |
| homeostatic | 9dpa | 137.7802742 | 103.9373817 | 120.858828 | -0.413729186 |
| homeostatic | 9dpa | 441.9692036 | 101.5755696 | 271.7723866 | -2.120708363 |
| homeostatic | 9dpa | 123.8733126 | 90.46251754 | 107.1679151 | -0.465124902 |
| homeostatic | 9dpa | 66.51760307 | 104.0415963 | 85.27959967 | 0.637383908 |
| homeostatic | 9dpa | 582.3011016 | 669.8846975 | 626.0928996 | 0.204478277 |
| homeostatic | 9dpa | 2532.064134 | 2810.889717 | 2671.476926 | 0.150761015 |
| homeostatic | 9dpa | 579.5042527 | 463.5527695 | 521.5285111 | -0.319145676 |
| homeostatic | 9dpa | 181.5985122 | 216.0194929 | 198.8090025 | 0.256494688 |
| homeostatic | 9dpa | 558.6769934 | 386.6949917 | 472.6859925 | -0.531164307 |
| homeostatic | 9dpa | 19.71557186 | 62.64340046 | 41.17948616 | 1.667950445 |
| homeostatic | 9dpa | 234.8944448 | 176.1668344 | 205.5306396 | -0.410483837 |
| homeostatic | 9dpa | 107.0977975 | 84.9818122 | 96.03980486 | -0.350037699 |
| homeostatic | 9dpa | 201.137535 | 169.7587756 | 185.4481553 | -0.254100398 |
| homeostatic | 9dpa | 27.06989582 | 13.20644289 | 20.13816936 | -1.006371298 |

| | | | | | |
|---|---|---|---|---|---|
| homeostatic | 9dpa | 35.20344954 | 6.01970373 | 20.61157664 | -2.533080431 |
| homeostatic | 9dpa | 32.839527 | 13.96771661 | 23.40362181 | -1.226181454 |
| homeostatic | 9dpa | 83.92397582 | 102.8328654 | 93.37842061 | 0.287065977 |
| homeostatic | 9dpa | 101.1993288 | 202.5511225 | 151.8752256 | 0.999279886 |
| homeostatic | 9dpa | 380.6000516 | 283.5718247 | 332.0859382 | -0.426588927 |
| homeostatic | 9dpa | 375.5945157 | 307.8476137 | 341.7210647 | -0.283693024 |
| homeostatic | 9dpa | 247.8949366 | 166.5710101 | 207.2329733 | -0.572043243 |
| homeostatic | 9dpa | 3723.873048 | 4498.87173 | 4111.372389 | 0.272953077 |
| homeostatic | 9dpa | 64.13430224 | 45.8910407 | 55.01267147 | -0.490279292 |
| homeostatic | 9dpa | 479.8961019 | 420.1715667 | 450.0338343 | -0.194830141 |
| homeostatic | 9dpa | 0 | 16.88143861 | 8.440719307 | 6.468646972 |
| homeostatic | 9dpa | 203.526063 | 108.0130265 | 155.7695447 | -0.91349336 |
| homeostatic | 9dpa | 305.769018 | 462.0921099 | 383.9305639 | 0.595077863 |
| homeostatic | 9dpa | 60.82309394 | 44.92726621 | 52.87518008 | -0.443010868 |
| homeostatic | 9dpa | 65.43909893 | 50.12806622 | 57.78358257 | -0.395895755 |
| homeostatic | 9dpa | 89.40185293 | 39.39427533 | 64.39806413 | -1.192520578 |
| homeostatic | 9dpa | 27.51342756 | 79.41399148 | 53.46370952 | 1.527368414 |
| homeostatic | 9dpa | 76.91992494 | 27.38713078 | 52.15352786 | -1.501695944 |
| homeostatic | 9dpa | 61.3673361 | 44.06071482 | 52.71402546 | -0.498096146 |
| homeostatic | 9dpa | 57.72151791 | 14.40255001 | 36.06203396 | -2.012280649 |
| homeostatic | 9dpa | 658.7020121 | 467.0599004 | 562.8809562 | -0.497752538 |
| homeostatic | 9dpa | 150.2907501 | 92.84153007 | 121.5661401 | -0.694104672 |
| homeostatic | 9dpa | 218.6046908 | 171.0315506 | 194.8181207 | -0.357923724 |
| homeostatic | 9dpa | 208.9555324 | 251.3829946 | 230.1692635 | 0.269094145 |
| homeostatic | 9dpa | 111.4304701 | 190.4148147 | 150.9226424 | 0.773113695 |
| homeostatic | 9dpa | 51.14000154 | 36.10751705 | 43.62375929 | -0.499654379 |
| homeostatic | 9dpa | 253.4007177 | 391.5172831 | 322.4590004 | 0.626403849 |
| homeostatic | 9dpa | 62.32205215 | 33.3348277 | 47.82843993 | -0.896836284 |
| homeostatic | 9dpa | 128.6982292 | 201.6991788 | 165.198704 | 0.652558555 |
| homeostatic | 9dpa | 227.2175699 | 128.4534373 | 177.8355036 | -0.828717899 |
| homeostatic | 9dpa | 135.1129534 | 21.70615185 | 78.40955261 | -2.63116679 |
| homeostatic | 9dpa | 43.8196345 | 19.16913647 | 31.49438548 | -1.182070755 |
| homeostatic | 9dpa | 26848.80724 | 30316.09418 | 28582.45071 | 0.175233575 |
| homeostatic | 9dpa | 77.80789315 | 53.84843741 | 65.82816528 | -0.527064566 |
| homeostatic | 9dpa | 0 | 16.66171584 | 8.330857922 | 6.448200416 |
| homeostatic | 9dpa | 0 | 16.66171584 | 8.330857922 | 6.448200416 |
| homeostatic | 9dpa | 71.04756406 | 92.6574552 | 81.85250963 | 0.377921572 |
| homeostatic | 9dpa | 49.73799856 | 35.97602579 | 42.85701218 | -0.47202403 |
| homeostatic | 9dpa | 10287.4984 | 11847.05018 | 11067.27429 | 0.203851119 |
| homeostatic | 9dpa | 25.304237 | 6.517724049 | 15.91098053 | -1.963680839 |
| homeostatic | 9dpa | 147.2629741 | 100.4095049 | 123.8362395 | -0.559767212 |
| homeostatic | 9dpa | 252.863371 | 112.9882376 | 182.9258043 | -1.160538833 |
| homeostatic | 9dpa | 118.3491257 | 77.60246223 | 97.97579398 | -0.611747744 |
| homeostatic | 9dpa | 105.7562735 | 192.8701604 | 149.313217 | 0.863915015 |
| homeostatic | 9dpa | 4352.907802 | 12950.95872 | 8651.933261 | 1.573000346 |

| | | | | | |
|---|---|---|---|---|---|
| homeostatic | 9dpa | 8458.166468 | 9943.045565 | 9200.606017 | 0.233607956 |
| homeostatic | 9dpa | 45.61786929 | 28.64963653 | 37.13375291 | -0.663875744 |
| homeostatic | 9dpa | 104.8759858 | 132.9916948 | 118.9338403 | 0.340297588 |
| homeostatic | 9dpa | 333.2498375 | 284.2935201 | 308.7716788 | -0.230535757 |
| homeostatic | 9dpa | 19.38360382 | 85.04192201 | 52.21276291 | 2.136940982 |
| homeostatic | 9dpa | 575.9987967 | 486.5139545 | 531.2563756 | -0.245020931 |
| homeostatic | 9dpa | 36.19623384 | 88.26857158 | 62.23240271 | 1.287177836 |
| homeostatic | 9dpa | 105.8855623 | 83.71557514 | 94.8005687 | -0.345610279 |
| homeostatic | 9dpa | 10.46597714 | 60.48284946 | 35.4744133 | 2.534513503 |
| homeostatic | 9dpa | 272.2732321 | 334.3500658 | 303.311649 | 0.29988937 |
| homeostatic | 9dpa | 103.5955734 | 37.92779664 | 70.761685 | -1.454451864 |
| homeostatic | 9dpa | 129.0719952 | 242.7533904 | 185.9126928 | 0.913337963 |
| homeostatic | 9dpa | 36.38866746 | 24.93259872 | 30.66063309 | -0.55437005 |
| homeostatic | 9dpa | 367.4047038 | 268.5846186 | 317.9946612 | -0.45310113 |
| homeostatic | 9dpa | 3.435202153 | 28.97092251 | 16.20306233 | 3.057504098 |
| homeostatic | 9dpa | 551.8575998 | 419.1453034 | 485.5014516 | -0.395253162 |
| homeostatic | 9dpa | 286.8969309 | 220.6826326 | 253.7897818 | -0.375088045 |
| homeostatic | 9dpa | 73.49978972 | 53.49872975 | 63.49925973 | -0.464051257 |
| homeostatic | 9dpa | 151.5893716 | 111.0813714 | 131.3353715 | -0.448496554 |
| homeostatic | 9dpa | 786.4951874 | 879.2660101 | 832.8805987 | 0.162305118 |
| homeostatic | 9dpa | 286.1460651 | 135.2588186 | 210.7024419 | -1.08068362 |
| homeostatic | 9dpa | 482.9505072 | 401.3259939 | 442.1382505 | -0.267221262 |
| homeostatic | 9dpa | 340.2714281 | 280.7569152 | 310.5141717 | -0.276604572 |
| homeostatic | 9dpa | 152.1942725 | 36.2928251 | 94.24354882 | -2.072975897 |
| homeostatic | 9dpa | 130.5183136 | 158.6494182 | 144.5838659 | 0.290258261 |
| homeostatic | 9dpa | 1786.662773 | 1434.492741 | 1610.577757 | -0.317589025 |
| homeostatic | 9dpa | 869.85112 | 974.2163805 | 922.0337502 | 0.162999028 |
| homeostatic | 9dpa | 0 | 16.47661855 | 8.238309273 | 6.430816971 |
| homeostatic | 9dpa | 137.6078575 | 222.4476681 | 180.0277628 | 0.696920718 |
| homeostatic | 9dpa | 65.15521698 | 37.7583631 | 51.45679004 | -0.802502902 |
| homeostatic | 9dpa | 33.97941535 | 99.95995148 | 66.96968342 | 1.554272263 |
| homeostatic | 9dpa | 163.4277163 | 124.9829628 | 144.2053396 | -0.390522466 |
| homeostatic | 9dpa | 32.81750622 | 56.21901399 | 44.51826011 | 0.762328202 |
| homeostatic | 9dpa | 103.0136109 | 52.52668127 | 77.77014609 | -0.964164832 |
| homeostatic | 9dpa | 935.3222595 | 737.4223638 | 836.3723116 | -0.342482792 |
| homeostatic | 9dpa | 0 | 16.40790683 | 8.203953413 | 6.426057045 |
| homeostatic | 9dpa | 104.017916 | 27.01396536 | 65.51594068 | -1.950403725 |
| homeostatic | 9dpa | 26.76564636 | 48.35971316 | 37.56267976 | 0.852463859 |
| homeostatic | 9dpa | 1255.756885 | 1503.008096 | 1379.38249 | 0.260612441 |
| homeostatic | 9dpa | 502.1093759 | 581.8803722 | 541.994874 | 0.21506726 |
| homeostatic | 9dpa | 1099.099157 | 941.3992309 | 1020.249194 | -0.223737847 |
| homeostatic | 9dpa | 32.69420595 | 53.75722871 | 43.22571733 | 0.721427071 |
| homeostatic | 9dpa | 533.6773732 | 468.0809132 | 500.8791432 | -0.188975943 |
| homeostatic | 9dpa | 364.6142637 | 314.8066959 | 339.7104798 | -0.210288713 |
| homeostatic | 9dpa | 11.95495229 | 69.73627423 | 40.84561326 | 2.545765129 |

| | | | | | |
|---|---|---|---|---|---|
| homeostatic | 9dpa | 5.976118662 | 55.57382582 | 30.77497224 | 3.217080806 |
| homeostatic | 9dpa | 534.8755 | 628.3493527 | 581.6124264 | 0.234920592 |
| homeostatic | 9dpa | 32.28001456 | 14.29762554 | 23.28882005 | -1.192977096 |
| homeostatic | 9dpa | 218.0077542 | 357.3835045 | 287.6956294 | 0.716056695 |
| homeostatic | 9dpa | 81.84708461 | 65.2842607 | 73.56567266 | -0.32047083 |
| homeostatic | 9dpa | 114.4450166 | 88.47389045 | 101.4594535 | -0.379505077 |
| homeostatic | 9dpa | 1718.714878 | 1988.261001 | 1853.487939 | 0.211468748 |
| homeostatic | 9dpa | 137.8019195 | 64.53439236 | 101.1681559 | -1.098867087 |
| homeostatic | 9dpa | 67.14865804 | 25.31415862 | 46.23140833 | -1.401647959 |
| homeostatic | 9dpa | 97.80030785 | 246.453275 | 172.1267914 | 1.333975637 |
| homeostatic | 9dpa | 91.56048556 | 67.66831285 | 79.61439921 | -0.442400732 |
| homeostatic | 9dpa | 53.07397829 | 109.080856 | 81.07741716 | 1.036541532 |
| homeostatic | 9dpa | 1817.761394 | 1640.619913 | 1729.190654 | -0.145597062 |
| homeostatic | 9dpa | 213.2286287 | 183.8191499 | 198.5238893 | -0.223903764 |
| homeostatic | 9dpa | 99.60837219 | 16.5510401 | 58.07970614 | -2.579295689 |
| homeostatic | 9dpa | 472.7474737 | 663.8269153 | 568.2871945 | 0.490015579 |
| homeostatic | 9dpa | 621.9000762 | 394.4264814 | 508.1632788 | -0.656990563 |
| homeostatic | 9dpa | 533.4359682 | 377.70383 | 455.5698991 | -0.49921713 |
| homeostatic | 9dpa | 89.87592298 | 137.8527201 | 113.8643215 | 0.610737434 |
| homeostatic | 9dpa | 435.3324637 | 511.5378833 | 473.4351735 | 0.231389115 |
| homeostatic | 9dpa | 927.9365121 | 733.2803686 | 830.6084403 | -0.341107028 |
| homeostatic | 9dpa | 206.7133763 | 339.3746183 | 273.0439973 | 0.71275019 |
| homeostatic | 9dpa | 1506.14191 | 1598.625981 | 1552.383946 | 0.085828589 |
| homeostatic | 9dpa | 390.1150457 | 535.1202312 | 462.6176385 | 0.457329156 |
| homeostatic | 9dpa | 951.2594234 | 1057.881087 | 1004.570255 | 0.150188283 |
| homeostatic | 9dpa | 188.103926 | 26.17473399 | 107.13933 | -2.840100069 |
| homeostatic | 9dpa | 491.913118 | 410.5598703 | 451.2364942 | -0.265049005 |
| homeostatic | 9dpa | 423.359576 | 549.2951656 | 486.3273708 | 0.3773188 |
| homeostatic | 9dpa | 65.50477364 | 26.45445741 | 45.97961552 | -1.308733213 |
| homeostatic | 9dpa | 660.5782358 | 557.3218431 | 608.9500394 | -0.245432246 |
| homeostatic | 9dpa | 89.03415464 | 232.5322527 | 160.7832037 | 1.386178927 |
| homeostatic | 9dpa | 644.656193 | 454.5836981 | 549.6199456 | -0.502659081 |
| homeostatic | 9dpa | 134.3518301 | 232.2933297 | 183.3225799 | 0.787798113 |
| homeostatic | 9dpa | 1469.655518 | 1189.583987 | 1329.619753 | -0.305486094 |
| homeostatic | 9dpa | 85.66766685 | 30.75498257 | 58.21132471 | -1.472652551 |
| homeostatic | 9dpa | 120.1138634 | 91.59539443 | 105.8546289 | -0.394080872 |
| homeostatic | 9dpa | 80.69147054 | 61.59129696 | 71.14138375 | -0.374434655 |
| homeostatic | 9dpa | 70.4349709 | 155.8490069 | 113.1419889 | 1.145003294 |
| homeostatic | 9dpa | 185.2117265 | 74.34364583 | 129.7776862 | -1.318298049 |
| homeostatic | 9dpa | 141.3269693 | 64.25946922 | 102.7932192 | -1.13705027 |
| homeostatic | 9dpa | 415.7102858 | 298.8859138 | 357.2980998 | -0.475257342 |
| homeostatic | 9dpa | 1649.02921 | 1256.194104 | 1452.611657 | -0.392045538 |
| homeostatic | 9dpa | 63.42947882 | 42.60627255 | 53.01787568 | -0.573329776 |
| homeostatic | 9dpa | 259.2010017 | 394.5435916 | 326.8722966 | 0.607764571 |
| homeostatic | 9dpa | 206.0378329 | 134.0105027 | 170.0241678 | -0.623452613 |

| | | | | | |
|---|---|---|---|---|---|
| homeostatic | 9dpa | 374.9967486 | 234.9715524 | 304.9841505 | -0.67605006 |
| homeostatic | 9dpa | 6.456539416 | 33.70871583 | 20.08262762 | 2.390034683 |
| homeostatic | 9dpa | 35.6210887 | 3.361580289 | 19.49133449 | -3.439859322 |
| homeostatic | 9dpa | 6.677128923 | 64.22205565 | 35.44959229 | 3.271256566 |
| homeostatic | 9dpa | 284.7719009 | 243.1218669 | 263.9468839 | -0.229917851 |
| homeostatic | 9dpa | 143.9362932 | 19.90360559 | 81.91994938 | -2.85327569 |
| homeostatic | 9dpa | 53.35936885 | 31.56952837 | 42.46444861 | -0.743021619 |
| homeostatic | 9dpa | 193.0490097 | 236.8910587 | 214.9700342 | 0.29295386 |
| homeostatic | 9dpa | 708.8335559 | 818.526549 | 763.6800524 | 0.20759895 |
| homeostatic | 9dpa | 128.9752596 | 155.8173436 | 142.3963016 | 0.282999993 |
| homeostatic | 9dpa | 132.6206591 | 65.48964957 | 99.05515434 | -1.015766104 |
| homeostatic | 9dpa | 1164.107795 | 979.0666753 | 1071.587235 | -0.251730623 |
| homeostatic | 9dpa | 45.16422386 | 14.33232627 | 29.74827507 | -1.654753481 |
| homeostatic | 9dpa | 3047.125455 | 3337.597246 | 3192.36135 | 0.131744185 |
| homeostatic | 9dpa | 34.3541048 | 86.45780852 | 60.40595666 | 1.331275588 |
| homeostatic | 9dpa | 169.8993004 | 119.8249192 | 144.8621098 | -0.506387391 |
| homeostatic | 9dpa | 168.9024491 | 231.2356184 | 200.0690337 | 0.456324942 |
| homeostatic | 9dpa | 1362.65695 | 1201.570302 | 1282.113626 | -0.17947349 |
| homeostatic | 9dpa | 457.3393987 | 379.4310871 | 418.3852429 | -0.268321441 |
| homeostatic | 9dpa | 1482.882182 | 1250.969834 | 1366.926008 | -0.244746581 |
| homeostatic | 9dpa | 163.9971298 | 128.5303086 | 146.2637192 | -0.348662384 |
| homeostatic | 9dpa | 86.24862996 | 26.96984825 | 56.6092391 | -1.673099676 |
| homeostatic | 9dpa | 54.91112607 | 33.93257318 | 44.42184963 | -0.675090571 |
| homeostatic | 9dpa | 480.6381298 | 428.2817452 | 454.4599375 | -0.170354306 |
| homeostatic | 9dpa | 9220.266694 | 10138.93467 | 9679.600684 | 0.137162715 |
| homeostatic | 9dpa | 344.7715437 | 419.4008274 | 382.0861856 | 0.281397366 |
| homeostatic | 9dpa | 5217.287009 | 5911.012043 | 5564.149526 | 0.180638557 |
| homeostatic | 9dpa | 44.49927423 | 27.99600293 | 36.24763858 | -0.653772306 |
| homeostatic | 9dpa | 89.19866494 | 116.1650781 | 102.6818715 | 0.370687558 |
| homeostatic | 9dpa | 271.2055407 | 320.4218546 | 295.8136977 | 0.247092686 |
| homeostatic | 9dpa | 121.0118543 | 93.37922579 | 107.19554 | -0.378680693 |
| homeostatic | 9dpa | 117.8394526 | 56.44282269 | 87.14113764 | -1.069420836 |
| homeostatic | 9dpa | 2.617837813 | 29.00430205 | 15.81106993 | 3.472969272 |
| homeostatic | 9dpa | 2457.79409 | 2684.282538 | 2571.038314 | 0.127643702 |
| homeostatic | 9dpa | 34.21162105 | 22.10467789 | 28.15814947 | -0.630074343 |
| homeostatic | 9dpa | 35.74893486 | 22.0388558 | 28.89389533 | -0.682128216 |
| homeostatic | 9dpa | 1891.086477 | 2298.659185 | 2094.872831 | 0.282242252 |
| homeostatic | 9dpa | 98.41341917 | 80.99800979 | 89.70571448 | -0.291846239 |
| homeostatic | 9dpa | 145.6784453 | 214.8674587 | 180.272952 | 0.565078581 |
| homeostatic | 9dpa | 1927.470136 | 1458.149504 | 1692.80982 | -0.402933862 |
| homeostatic | 9dpa | 79.05605157 | 61.63298655 | 70.34451906 | -0.343969763 |
| homeostatic | 9dpa | 31.13462604 | 65.15048354 | 48.14255479 | 1.067058887 |
| homeostatic | 9dpa | 79.453783 | 55.45514982 | 67.45446641 | -0.504713174 |
| homeostatic | 9dpa | 25.76473101 | 12.47038946 | 19.11756023 | -1.041328724 |
| homeostatic | 9dpa | 52.52921587 | 80.91067737 | 66.71994662 | 0.612838588 |

| | | | | | |
|---|---|---|---|---|---|
| homeostatic | 9dpa | 113.689294 | 29.040191 | 71.36474251 | -1.972367183 |
| homeostatic | 9dpa | 220.9308723 | 280.5165561 | 250.7237142 | 0.341551298 |
| homeostatic | 9dpa | 67.34175664 | 102.2150756 | 84.77841614 | 0.604172807 |
| homeostatic | 9dpa | 660.8508867 | 575.9743468 | 618.4126167 | -0.194920357 |
| homeostatic | 9dpa | 2.496008943 | 49.89996014 | 26.19798454 | 4.328494891 |
| homeostatic | 9dpa | 352.1490759 | 471.7579397 | 411.9535078 | 0.423599949 |
| homeostatic | 9dpa | 47.53593606 | 24.1836023 | 35.85976918 | -0.969559057 |
| homeostatic | 9dpa | 177.8460159 | 210.0263448 | 193.9361803 | 0.241748867 |
| homeostatic | 9dpa | 3472.302427 | 4005.700539 | 3739.001483 | 0.206085658 |
| homeostatic | 9dpa | 16.62172685 | 30.68553927 | 23.65363306 | 0.865788708 |
| homeostatic | 9dpa | 7351.79298 | 4756.571325 | 6054.182153 | -0.628129702 |
| homeostatic | 9dpa | 40.23055525 | 64.44130598 | 52.33593061 | 0.667890715 |
| homeostatic | 9dpa | 21.64450106 | 33.17543193 | 27.4099665 | 0.621785884 |
| homeostatic | 9dpa | 180.6783383 | 219.4423338 | 200.060336 | 0.284234781 |
| homeostatic | 9dpa | 35.10276255 | 18.03916999 | 26.57096627 | -0.96221584 |
| homeostatic | 9dpa | 51.58934092 | 87.54346054 | 69.56640073 | 0.768374835 |
| homeostatic | 9dpa | 111.3138401 | 149.2221645 | 130.2680023 | 0.426515408 |
| homeostatic | 9dpa | 61.77424651 | 105.8915739 | 83.83291021 | 0.780278157 |
| homeostatic | 9dpa | 90.65523486 | 67.91676058 | 79.28599772 | -0.413723427 |
| homeostatic | 9dpa | 845.7113826 | 930.4075899 | 888.0594863 | 0.134768257 |
| homeostatic | 9dpa | 55.72409111 | 73.08993302 | 64.40701207 | 0.391507212 |
| homeostatic | 9dpa | 429.2823535 | 300.9209636 | 365.1016586 | -0.513802172 |
| homeostatic | 9dpa | 81.2562168 | 138.9543464 | 110.1052816 | 0.773511688 |
| homeostatic | 9dpa | 209.0018303 | 569.3125753 | 389.1572028 | 1.445717927 |
| homeostatic | 9dpa | 2020.3344 | 1801.846268 | 1911.090334 | -0.16614118 |
| homeostatic | 9dpa | 578.7017994 | 670.4178867 | 624.5598431 | 0.215193389 |
| homeostatic | 9dpa | 384.772047 | 296.5969242 | 340.6844856 | -0.376764997 |
| homeostatic | 9dpa | 54.1250823 | 34.41776778 | 44.27142504 | -0.643746755 |
| homeostatic | 9dpa | 79.81200634 | 44.37631843 | 62.09416238 | -0.847826016 |
| homeostatic | 9dpa | 56.98991046 | 8.619506293 | 32.80470838 | -2.722891352 |
| homeostatic | 9dpa | 48.48169508 | 16.56570868 | 32.52370188 | -1.545982031 |
| homeostatic | 9dpa | 104.669122 | 9.47354445 | 57.0713332 | -3.477730318 |
| homeostatic | 9dpa | 12.61149093 | 32.19109568 | 22.40129331 | 1.362645837 |
| homeostatic | 9dpa | 238.4027388 | 177.3564991 | 207.879619 | -0.429296172 |
| homeostatic | 9dpa | 731.0233178 | 570.4878886 | 650.7556032 | -0.354909734 |
| homeostatic | 9dpa | 2.858143708 | 29.21383174 | 16.03598772 | 3.352751044 |
| homeostatic | 9dpa | 35.20135946 | 49.26913471 | 42.23524708 | 0.490770015 |
| homeostatic | 9dpa | 116.0649592 | 67.27177541 | 91.66836728 | -0.781855554 |
| homeostatic | 9dpa | 1537.870183 | 2034.791316 | 1786.330749 | 0.403270932 |
| homeostatic | 9dpa | 225.4575988 | 192.6515779 | 209.0545883 | -0.225648843 |
| homeostatic | 9dpa | 64.09407892 | 43.03860969 | 53.56634431 | -0.566295206 |
| homeostatic | 9dpa | 75.23872292 | 54.17307702 | 64.70589997 | -0.488182053 |
| homeostatic | 9dpa | 170.2405606 | 141.9436661 | 156.0921133 | -0.263284837 |
| homeostatic | 9dpa | 1296.68286 | 1624.507101 | 1460.594981 | 0.326166009 |
| homeostatic | 9dpa | 936.9322753 | 1158.863566 | 1047.897921 | 0.308282804 |

| | | | | | |
|---|---|---|---|---|---|
| homeostatic | 9dpa | 54.01906605 | 30.85058858 | 42.43482731 | -0.809904381 |
| homeostatic | 9dpa | 36.63955545 | 3.779863182 | 20.20970932 | -3.275036079 |
| homeostatic | 9dpa | 35.6456049 | 13.37286941 | 24.50923716 | -1.433570025 |
| homeostatic | 9dpa | 2931.059023 | 3565.976282 | 3248.517652 | 0.283355776 |
| homeostatic | 9dpa | 2405.580746 | 2050.296123 | 2227.938435 | -0.231908951 |
| homeostatic | 9dpa | 92.56210037 | 125.8396075 | 109.2008539 | 0.440595854 |
| homeostatic | 9dpa | 361.5142864 | 316.4777675 | 338.996027 | -0.187953536 |
| homeostatic | 9dpa | 37.35942898 | 19.64713187 | 28.50328042 | -0.933926628 |
| homeostatic | 9dpa | 346.7148556 | 275.3909296 | 311.0528926 | -0.331989913 |
| homeostatic | 9dpa | 45.36006708 | 86.81901068 | 66.08953888 | 0.93273766 |
| homeostatic | 9dpa | 261.782853 | 182.3380228 | 222.0604379 | -0.523583812 |
| homeostatic | 9dpa | 32.84459798 | 69.72422832 | 51.28441315 | 1.084311471 |
| homeostatic | 9dpa | 44.68388187 | 12.1016148 | 28.39274834 | -1.898023749 |
| homeostatic | 9dpa | 251.5359392 | 198.5798434 | 225.0578913 | -0.342098145 |
| homeostatic | 9dpa | 4.173205577 | 38.94640262 | 21.5598041 | 3.23039202 |
| homeostatic | 9dpa | 783.3492625 | 872.2059636 | 827.777613 | 0.156458618 |
| homeostatic | 9dpa | 233.02 | 206.2764275 | 219.6482137 | -0.178535997 |
| homeostatic | 9dpa | 62.91554038 | 42.05401404 | 52.48477721 | -0.590834105 |
| homeostatic | 9dpa | 30.61526863 | 15.69282577 | 23.1540472 | -0.94477849 |
| homeostatic | 9dpa | 18.02917658 | 38.01539389 | 28.02228523 | 1.067182 |
| homeostatic | 9dpa | 212.3526717 | 176.323245 | 194.3379584 | -0.271037122 |
| homeostatic | 9dpa | 24.54678941 | 6.372199896 | 15.45949465 | -1.921332893 |
| homeostatic | 9dpa | 210.3896795 | 291.7287779 | 251.0592287 | 0.47123305 |
| homeostatic | 9dpa | 150.3666709 | 238.2615799 | 194.3141254 | 0.662318247 |
| homeostatic | 9dpa | 447.524001 | 736.5263067 | 592.0251538 | 0.720022247 |
| homeostatic | 9dpa | 991.2641663 | 886.7380173 | 939.0010918 | -0.162016687 |
| homeostatic | 9dpa | 13.84562222 | 55.7472515 | 34.79643686 | 2.012110304 |
| homeostatic | 9dpa | 55.58485701 | 87.26446367 | 71.42466034 | 0.644909185 |
| homeostatic | 9dpa | 52.09322382 | 20.22147362 | 36.15734872 | -1.349961435 |
| homeostatic | 9dpa | 117.9159404 | 213.8435741 | 165.8797572 | 0.854997262 |
| homeostatic | 9dpa | 880.2118667 | 588.2254259 | 734.2186463 | -0.583262816 |
| homeostatic | 9dpa | 92.63939085 | 20.91391805 | 56.77665445 | -2.138046117 |
| homeostatic | 9dpa | 34.62309271 | 5.962869976 | 20.29298134 | -2.530220466 |
| homeostatic | 9dpa | 88.52357818 | 122.6878912 | 105.6057347 | 0.466618628 |
| homeostatic | 9dpa | 3239.304246 | 3759.434494 | 3499.36937 | 0.215442928 |
| homeostatic | 9dpa | 87.50210427 | 118.5672639 | 103.0346841 | 0.445164313 |
| homeostatic | 9dpa | 259.0410122 | 323.0224917 | 291.031752 | 0.321081818 |
| homeostatic | 9dpa | 145.8270505 | 113.7716133 | 129.7993319 | -0.36740367 |
| homeostatic | 9dpa | 116.4348952 | 80.03415199 | 98.23452358 | -0.534239343 |
| homeostatic | 9dpa | 317.7691461 | 238.9181177 | 278.3436319 | -0.412228041 |
| homeostatic | 9dpa | 6240.366222 | 5286.70711 | 5763.536666 | -0.239486754 |
| homeostatic | 9dpa | 39.36167508 | 4.016104631 | 21.68888986 | -3.29102906 |
| homeostatic | 9dpa | 767.7486888 | 486.7991291 | 627.2739089 | -0.657495762 |
| homeostatic | 9dpa | 167.7856013 | 84.84506857 | 126.3153349 | -0.983357627 |
| homeostatic | 9dpa | 181.5477926 | 373.5153045 | 277.5315485 | 1.040376267 |

| | | | | | |
|---|---|---|---|---|---|
| homeostatic | 9dpa | 364.8997525 | 424.4086635 | 394.654208 | 0.212840365 |
| homeostatic | 9dpa | 615.6119917 | 740.1276468 | 677.8698193 | 0.268058948 |
| homeostatic | 9dpa | 278.2043082 | 387.5233075 | 332.8638078 | 0.478379197 |
| homeostatic | 9dpa | 35.64761816 | 103.4852472 | 69.56643266 | 1.538613888 |
| homeostatic | 9dpa | 1590.783644 | 1798.033938 | 1694.408791 | 0.178146477 |
| homeostatic | 9dpa | 132.1425313 | 83.67452234 | 107.9085268 | -0.65375345 |
| homeostatic | 9dpa | 81.88485212 | 57.24294119 | 69.56389666 | -0.523283962 |
| homeostatic | 9dpa | 79.46664428 | 59.06528422 | 69.26596425 | -0.432178307 |
| homeostatic | 9dpa | 88.76856638 | 68.78869603 | 78.77863121 | -0.375189664 |
| homeostatic | 9dpa | 104.7789653 | 82.1771569 | 93.47806109 | -0.355862133 |
| homeostatic | 9dpa | 315.0594517 | 177.6518557 | 246.3556537 | -0.827419172 |
| homeostatic | 9dpa | 24.35775684 | 56.84257654 | 40.60016669 | 1.215736114 |
| homeostatic | 9dpa | 313.6456798 | 376.199995 | 344.9228374 | 0.263720446 |
| homeostatic | 9dpa | 259.303717 | 302.7558961 | 281.0298066 | 0.228729243 |
| homeostatic | 9dpa | 388.3683327 | 231.3241707 | 309.8462517 | -0.750569913 |
| homeostatic | 9dpa | 122.4069192 | 168.6078717 | 145.5073954 | 0.461589142 |
| homeostatic | 9dpa | 213.8352801 | 254.0563953 | 233.9458377 | 0.2420173 |
| homeostatic | 9dpa | 3325.191795 | 4328.567625 | 3826.87971 | 0.380284393 |
| homeostatic | 9dpa | 71.81607303 | 155.9328826 | 113.8744778 | 1.123116669 |
| homeostatic | 9dpa | 48.43400007 | 23.57136251 | 36.00268129 | -1.028770459 |
| homeostatic | 9dpa | 83.29320266 | 54.78381597 | 69.03850932 | -0.606001867 |
| homeostatic | 9dpa | 402.6273087 | 326.7646493 | 364.695979 | -0.301409044 |
| homeostatic | 9dpa | 24.452608 | 55.26902558 | 39.86081679 | 1.177425829 |
| homeostatic | 9dpa | 154.7283144 | 76.68309057 | 115.7057025 | -1.013648485 |
| homeostatic | 9dpa | 9809.311942 | 14691.66654 | 12250.48924 | 0.582747244 |
| homeostatic | 9dpa | 1183.316873 | 623.3097118 | 903.3132922 | -0.924638232 |
| homeostatic | 9dpa | 324.0810636 | 218.802821 | 271.4419423 | -0.56819444 |
| homeostatic | 9dpa | 21.20865549 | 136.4542854 | 78.83147044 | 2.685494061 |
| homeostatic | 9dpa | 501.6080952 | 576.5999767 | 539.1040359 | 0.198417583 |
| homeostatic | 9dpa | 612.9152433 | 785.5486718 | 699.2319575 | 0.359269424 |
| homeostatic | 9dpa | 242.3121859 | 279.4362927 | 260.8742393 | 0.207149953 |
| homeostatic | 9dpa | 39.96013231 | 101.8432677 | 70.90170003 | 1.34382865 |
| homeostatic | 9dpa | 171.8175292 | 27.39863631 | 99.60808273 | -2.646517251 |
| homeostatic | 9dpa | 188.9115864 | 73.26036033 | 131.0859734 | -1.368837447 |
| homeostatic | 9dpa | 549.0704357 | 48.56217451 | 298.8163051 | -3.499005062 |
| homeostatic | 9dpa | 128.4371892 | 103.3270718 | 115.8821305 | -0.321139324 |
| homeostatic | 9dpa | 36.16778666 | 65.23208194 | 50.6999343 | 0.86238573 |
| homeostatic | 9dpa | 46.126751 | 12.08903336 | 29.10789218 | -1.921417899 |
| homeostatic | 9dpa | 47.94144594 | 87.32237103 | 67.63190849 | 0.871270127 |
| homeostatic | 9dpa | 99.58304506 | 66.42227681 | 83.00266094 | -0.586231718 |
| homeostatic | 9dpa | 56.05811933 | 7.060221041 | 31.55917019 | -2.985906905 |
| homeostatic | 9dpa | 2645.967083 | 3128.117165 | 2887.042124 | 0.24191159 |
| homeostatic | 9dpa | 1142.434073 | 955.425655 | 1048.929864 | -0.25641339 |
| homeostatic | 9dpa | 14.61440017 | 51.0866814 | 32.85054079 | 1.80356759 |
| homeostatic | 9dpa | 75.62221008 | 141.9969986 | 108.8096044 | 0.908671231 |

| | | | | | |
|---|---|---|---|---|---|
| homeostatic | 9dpa | 4526.956268 | 5407.214592 | 4967.08543 | 0.256648716 |
| homeostatic | 9dpa | 140.8505894 | 37.96167341 | 89.40613142 | -1.887233995 |
| homeostatic | 9dpa | 93.24515516 | 45.51387055 | 69.37951286 | -1.034871477 |
| homeostatic | 9dpa | 49.02696127 | 23.50246534 | 36.2647133 | -1.050214285 |
| homeostatic | 9dpa | 76.19104092 | 61.31192493 | 68.75148292 | -0.324405931 |
| homeostatic | 9dpa | 138.8376291 | 37.96871068 | 88.40316987 | -1.870997102 |
| homeostatic | 9dpa | 571.6448219 | 775.836836 | 673.740829 | 0.441863915 |
| homeostatic | 9dpa | 190.8421609 | 156.0610188 | 173.4515898 | -0.289856655 |
| homeostatic | 9dpa | 78.93557571 | 46.80561138 | 62.87059355 | -0.755570129 |
| homeostatic | 9dpa | 9702.981489 | 11777.71513 | 10740.34831 | 0.279606224 |
| homeostatic | 9dpa | 137.979127 | 104.0829156 | 121.0310213 | -0.395192263 |
| homeostatic | 9dpa | 253.9770928 | 117.344477 | 185.6607849 | -1.113711148 |
| homeostatic | 9dpa | 1729.258778 | 1487.535286 | 1608.397032 | -0.216159347 |
| homeostatic | 9dpa | 78.00734473 | 108.740553 | 93.37394884 | 0.480707453 |
| homeostatic | 9dpa | 81.86405825 | 124.4913298 | 103.177694 | 0.612361331 |
| homeostatic | 9dpa | 209.5456613 | 237.9709536 | 223.7583075 | 0.185930452 |
| homeostatic | 9dpa | 29541.89146 | 34855.43959 | 32198.66552 | 0.238681567 |
| homeostatic | 9dpa | 56.40619147 | 31.35380285 | 43.87999716 | -0.852904058 |
| homeostatic | 9dpa | 385.926922 | 539.6159276 | 462.7714248 | 0.48430677 |
| homeostatic | 9dpa | 993.0429768 | 803.3871185 | 898.2150477 | -0.307377077 |
| homeostatic | 9dpa | 107.9953682 | 68.53694533 | 88.26615676 | -0.656265048 |
| homeostatic | 9dpa | 204.3109868 | 240.8687979 | 222.5898923 | 0.239475152 |
| homeostatic | 9dpa | 49.73979647 | 84.99461398 | 67.36720523 | 0.773391081 |
| homeostatic | 9dpa | 129.2304471 | 152.0024265 | 140.6164368 | 0.229208327 |
| homeostatic | 9dpa | 62.7768081 | 48.69525113 | 55.73602962 | -0.359561457 |
| homeostatic | 9dpa | 93.30828171 | 76.29672952 | 84.80250562 | -0.302937795 |
| homeostatic | 9dpa | 633.2820768 | 825.7946204 | 729.5383486 | 0.383711937 |
| homeostatic | 9dpa | 32.48412412 | 21.86180008 | 27.1729621 | -0.572740455 |
| homeostatic | 9dpa | 90.27312455 | 74.36186591 | 82.31749523 | -0.287637291 |
| homeostatic | 9dpa | 34.4473854 | 23.3554057 | 28.90139555 | -0.574563252 |
| homeostatic | 9dpa | 227.6259703 | 292.3474379 | 259.9867041 | 0.365243298 |
| homeostatic | 9dpa | 3717.813886 | 3124.937082 | 3421.375484 | -0.251077286 |
| homeostatic | 9dpa | 801.7682775 | 573.7022141 | 687.7352458 | -0.483325808 |
| homeostatic | 9dpa | 2318.97957 | 3922.131151 | 3120.55536 | 0.758011479 |
| homeostatic | 9dpa | 38.48107234 | 55.21971833 | 46.85039534 | 0.517594453 |
| homeostatic | 9dpa | 2426.829891 | 2918.635159 | 2672.732525 | 0.266535831 |
| homeostatic | 9dpa | 312.2027974 | 367.2180197 | 339.7104086 | 0.236329814 |
| homeostatic | 9dpa | 646.2218096 | 427.5980352 | 536.9099224 | -0.593852422 |
| homeostatic | 9dpa | 699.6494804 | 850.4621718 | 775.0558261 | 0.282582067 |
| homeostatic | 9dpa | 76.32340131 | 103.0186345 | 89.67101788 | 0.436638009 |
| homeostatic | 9dpa | 55.61007356 | 70.47460649 | 63.04234002 | 0.33634543 |
| homeostatic | 9dpa | 406.3152482 | 337.0399977 | 371.6776229 | -0.27282177 |
| homeostatic | 9dpa | 95.66338751 | 55.25984866 | 75.46161809 | -0.781098375 |
| homeostatic | 9dpa | 9.306845551 | 66.87936126 | 38.0931034 | 2.848083443 |
| homeostatic | 9dpa | 432.0540775 | 292.3926463 | 362.2233619 | -0.560945858 |

| | | | | | |
|---|---|---|---|---|---|
| homeostatic | 9dpa | 963.566493 | 590.5796545 | 777.0730738 | -0.705750985 |
| homeostatic | 9dpa | 28.73647928 | 49.38714503 | 39.06181215 | 0.787790824 |
| homeostatic | 9dpa | 1900.8865 | 1752.69682 | 1826.79166 | -0.118864212 |
| homeostatic | 9dpa | 71.08095176 | 49.85663262 | 60.46879219 | -0.523898915 |
| homeostatic | 9dpa | 199.2771721 | 156.178665 | 177.7279186 | -0.358666264 |
| homeostatic | 9dpa | 270.3610196 | 188.0536013 | 229.2073105 | -0.526592061 |
| homeostatic | 9dpa | 163.7535995 | 71.08378713 | 117.4186933 | -1.201144774 |
| homeostatic | 9dpa | 35.37361031 | 67.66357536 | 51.51859283 | 0.94113181 |
| homeostatic | 9dpa | 41.81213539 | 27.76327056 | 34.78770298 | -0.607001834 |
| homeostatic | 9dpa | 196.4957473 | 239.270966 | 217.8833566 | 0.292762519 |
| homeostatic | 9dpa | 418.4516813 | 477.9100152 | 448.1808483 | 0.191043157 |
| homeostatic | 9dpa | 104.6906966 | 66.3417785 | 85.51623756 | -0.66730809 |
| homeostatic | 9dpa | 16.9985046 | 57.07561998 | 37.03706229 | 1.747749084 |
| homeostatic | 9dpa | 147.6654758 | 171.0589623 | 159.362219 | 0.212848278 |
| homeostatic | 9dpa | 1766.788625 | 1961.683206 | 1864.235916 | 0.152197975 |
| homeostatic | 9dpa | 348.2425713 | 293.6442789 | 320.9434251 | -0.245252469 |
| homeostatic | 9dpa | 30.54677015 | 52.6339386 | 41.59035437 | 0.787791956 |
| homeostatic | 9dpa | 6.398915218 | 66.94341186 | 36.67116354 | 3.390998242 |
| homeostatic | 9dpa | 78.82703971 | 58.14146862 | 68.48425416 | -0.455951932 |
| homeostatic | 9dpa | 339.2854045 | 280.1326874 | 309.709046 | -0.273323214 |
| homeostatic | 9dpa | 130.0879811 | 79.30102849 | 104.6945048 | -0.70871832 |
| homeostatic | 9dpa | 85.92701812 | 171.956158 | 128.941588 | 1.003373407 |
| homeostatic | 9dpa | 62.58772585 | 19.56004768 | 41.07388676 | -1.679770557 |
| homeostatic | 9dpa | 232.2609999 | 264.2052182 | 248.233109 | 0.185290439 |
| homeostatic | 9dpa | 107.919143 | 27.16469347 | 67.54191823 | -1.993540603 |
| homeostatic | 9dpa | 1343.876206 | 1126.2914 | 1235.083803 | -0.253348949 |
| homeostatic | 9dpa | 82.50894108 | 65.77798617 | 74.14346362 | -0.333869128 |
| homeostatic | 9dpa | 391.7711928 | 297.3431062 | 344.5571495 | -0.397433803 |
| homeostatic | 9dpa | 71.68058862 | 53.46868713 | 62.57463787 | -0.435058608 |
| homeostatic | 9dpa | 86.28513901 | 56.46565846 | 71.37539873 | -0.605644231 |
| homeostatic | 9dpa | 309.6385911 | 243.6287236 | 276.6336574 | -0.351423043 |
| homeostatic | 9dpa | 37.86770159 | 24.71441837 | 31.29105998 | -0.607209262 |
| homeostatic | 9dpa | 24.31550602 | 47.55266675 | 35.93408638 | 0.954608534 |
| homeostatic | 9dpa | 3075.923281 | 3497.183931 | 3286.553606 | 0.18521821 |
| homeostatic | 9dpa | 130.0411329 | 82.76813586 | 106.4046344 | -0.652470736 |
| homeostatic | 9dpa | 194.2518532 | 318.1608785 | 256.2063659 | 0.710179241 |
| homeostatic | 9dpa | 2500.006849 | 2213.390113 | 2356.698481 | -0.17550817 |
| homeostatic | 9dpa | 90.23971147 | 112.6090661 | 101.4243888 | 0.318589268 |
| homeostatic | 9dpa | 357.4530899 | 472.2573151 | 414.8552025 | 0.401951786 |
| homeostatic | 9dpa | 5.411980197 | 52.73237934 | 29.07217977 | 3.2722227 |
| homeostatic | 9dpa | 58.74619967 | 22.67760354 | 40.7119016 | -1.374509826 |
| homeostatic | 9dpa | 2091.387703 | 1479.782642 | 1785.585173 | -0.499896943 |
| homeostatic | 9dpa | 1354.210655 | 1558.711126 | 1456.46089 | 0.203945414 |
| homeostatic | 9dpa | 431.4584458 | 311.4624555 | 371.4604507 | -0.467233003 |
| homeostatic | 9dpa | 118.7523869 | 94.32136221 | 106.5368745 | -0.346996687 |

| | | | | | |
|---|---|---|---|---|---|
| homeostatic | 9dpa | 7177.927772 | 8520.322653 | 7849.125213 | 0.247552409 |
| homeostatic | 9dpa | 337.3106601 | 460.628302 | 398.9694811 | 0.448288744 |
| homeostatic | 9dpa | 29.10315711 | 65.19035982 | 47.14675846 | 1.163009677 |
| homeostatic | 9dpa | 45473.55417 | 41162.99732 | 43318.27575 | -0.143655762 |
| homeostatic | 9dpa | 244.1768012 | 199.2082463 | 221.6925238 | -0.302429748 |
| homeostatic | 9dpa | 117.3786744 | 88.09405684 | 102.7363656 | -0.419838398 |
| homeostatic | 9dpa | 167.6336647 | 503.6604022 | 335.6470335 | 1.586665399 |
| homeostatic | 9dpa | 28.45926817 | 43.03726319 | 35.74826568 | 0.585915115 |
| homeostatic | 9dpa | 1403.724109 | 1209.969416 | 1306.846762 | -0.214213878 |
| homeostatic | 9dpa | 30.59750921 | 193.0145082 | 111.8060087 | 2.65777888 |
| homeostatic | 9dpa | 34.90783061 | 23.84791352 | 29.37787206 | -0.53083089 |
| homeostatic | 9dpa | 1604.233031 | 1901.40205 | 1752.817541 | 0.246390544 |
| homeostatic | 9dpa | 79.78277497 | 101.0263025 | 90.40453875 | 0.332328941 |
| homeostatic | 9dpa | 852.8434298 | 969.8814515 | 911.3624407 | 0.187684625 |
| homeostatic | 9dpa | 117.089055 | 160.7528815 | 138.9209683 | 0.455501434 |
| homeostatic | 9dpa | 498.1828051 | 673.3421908 | 585.7624979 | 0.433877224 |
| homeostatic | 9dpa | 166.9584873 | 138.4432277 | 152.7008575 | -0.266956 |
| homeostatic | 9dpa | 88.69491727 | 123.8786015 | 106.2867594 | 0.480977471 |
| homeostatic | 9dpa | 96.76468349 | 65.47512638 | 81.11990493 | -0.57036031 |
| homeostatic | 9dpa | 83.39356233 | 31.46403412 | 57.42879823 | -1.407709831 |
| homeostatic | 9dpa | 122.6758187 | 92.55667266 | 107.6162457 | -0.401634778 |
| homeostatic | 9dpa | 40.11053942 | 99.38472689 | 69.74763316 | 1.310097915 |
| homeostatic | 9dpa | 114.8644438 | 85.46999122 | 100.1672175 | -0.434309757 |
| homeostatic | 9dpa | 54.13409491 | 15.81446313 | 34.97427902 | -1.771929732 |
| homeostatic | 9dpa | 345.2927643 | 183.6249936 | 264.4588789 | -0.910703775 |
| homeostatic | 9dpa | 78.48197837 | 119.8682946 | 99.1751365 | 0.611673992 |
| homeostatic | 9dpa | 16.2306595 | 90.43123915 | 53.33094932 | 2.476157342 |
| homeostatic | 9dpa | 14.00900399 | 51.99170526 | 33.00035462 | 1.892295051 |
| homeostatic | 9dpa | 339.3904535 | 143.9979951 | 241.6942243 | -1.23835299 |
| homeostatic | 9dpa | 66.24214831 | 46.91218689 | 56.5771676 | -0.483955651 |
| homeostatic | 9dpa | 58.3969054 | 21.79255224 | 40.09472882 | -1.422662186 |
| homeostatic | 9dpa | 1761.472255 | 2046.854831 | 1904.163543 | 0.217174444 |
| homeostatic | 9dpa | 128.7930222 | 407.5854611 | 268.1892417 | 1.662751631 |
| homeostatic | 9dpa | 50.22101977 | 9.595277009 | 29.90814839 | -2.372187341 |
| homeostatic | 9dpa | 11.21639453 | 59.07103195 | 35.14371324 | 2.391977782 |
| homeostatic | 9dpa | 2684.210665 | 2946.933739 | 2815.572202 | 0.134649995 |
| homeostatic | 9dpa | 13.07604414 | 138.956473 | 76.01625858 | 3.411758468 |
| homeostatic | 9dpa | 715.6347974 | 954.8437077 | 835.2392526 | 0.417268915 |
| homeostatic | 9dpa | 905.5955826 | 798.3433649 | 851.9694738 | -0.179801108 |
| homeostatic | 9dpa | 29.8594126 | 44.60263638 | 37.23102449 | 0.564370706 |
| homeostatic | 9dpa | 362.3621843 | 311.0357775 | 336.6989809 | -0.219842343 |
| homeostatic | 9dpa | 22.41375064 | 35.01107949 | 28.71241507 | 0.653024849 |
| homeostatic | 9dpa | 291.8391639 | 79.41462244 | 185.6268932 | -1.874471739 |
| homeostatic | 9dpa | 21.99467494 | 41.55051658 | 31.77259576 | 0.907034038 |
| homeostatic | 9dpa | 1357.799596 | 1229.709815 | 1293.754706 | -0.142972652 |

| | | | | | |
|---|---|---|---|---|---|
| homeostatic | 9dpa | 63.85622029 | 25.72219694 | 44.78920862 | -1.312636308 |
| homeostatic | 9dpa | 23.31795629 | 35.2111355 | 29.2645459 | 0.594827786 |
| homeostatic | 9dpa | 209.3918772 | 350.6597827 | 280.02583 | 0.742432491 |
| homeostatic | 9dpa | 148.683018 | 78.551005 | 113.6170115 | -0.922163753 |
| homeostatic | 9dpa | 1110.342147 | 941.1254465 | 1025.733797 | -0.238411 |
| homeostatic | 9dpa | 152.3068491 | 128.6940486 | 140.5004488 | -0.250229681 |
| homeostatic | 9dpa | 826.7901243 | 1056.000668 | 941.3953964 | 0.35273787 |
| homeostatic | 9dpa | 676.9398532 | 807.3679086 | 742.1538809 | 0.254660982 |
| homeostatic | 9dpa | 303.1626234 | 196.3136403 | 249.7381318 | -0.626866529 |
| homeostatic | 9dpa | 401.7619994 | 481.3947546 | 441.578377 | 0.261388609 |
| homeostatic | 9dpa | 11.63882642 | 29.47672439 | 20.55777541 | 1.353509673 |
| homeostatic | 9dpa | 1099.827981 | 1246.913178 | 1173.37058 | 0.182556118 |
| homeostatic | 9dpa | 226.2247541 | 149.0648109 | 187.6447825 | -0.606263063 |
| homeostatic | 9dpa | 100.7863064 | 23.84849801 | 62.3174022 | -2.07142726 |
| homeostatic | 9dpa | 8.476116333 | 46.19685548 | 27.33648591 | 2.439237403 |
| homeostatic | 9dpa | 30.57465769 | 18.74568269 | 24.66017019 | -0.722618542 |
| homeostatic | 9dpa | 102.4227733 | 74.45530509 | 88.43903919 | -0.461506924 |
| homeostatic | 9dpa | 43.9165357 | 92.45157238 | 68.18405404 | 1.074402694 |
| homeostatic | 9dpa | 8022.326847 | 6519.163946 | 7270.745396 | -0.299171089 |
| homeostatic | 9dpa | 545.3608191 | 627.169132 | 586.2649755 | 0.200891647 |
| homeostatic | 9dpa | 534.3519115 | 475.0225725 | 504.687242 | -0.171587625 |
| homeostatic | 9dpa | 299.6135222 | 254.2141492 | 276.9138357 | -0.235839686 |
| homeostatic | 9dpa | 246.6193906 | 355.3569021 | 300.9881464 | 0.527605672 |
| homeostatic | 9dpa | 37.16126889 | 51.59754981 | 44.37940935 | 0.457255213 |
| homeostatic | 9dpa | 73.58843418 | 111.2258946 | 92.40716439 | 0.605109391 |
| homeostatic | 9dpa | 70.91313742 | 57.11270365 | 64.01292054 | -0.32198954 |
| homeostatic | 9dpa | 329.8920471 | 274.9541668 | 302.4231069 | -0.264864447 |
| homeostatic | 9dpa | 497.9961297 | 446.0638115 | 472.0299706 | -0.164041951 |
| homeostatic | 9dpa | 185.2174899 | 141.7431338 | 163.4803118 | -0.381616871 |
| homeostatic | 9dpa | 51.87824044 | 31.93136143 | 41.90480093 | -0.715974595 |
| homeostatic | 9dpa | 143.0623321 | 119.710901 | 131.3866166 | -0.267383764 |
| homeostatic | 9dpa | 129.480284 | 70.80182536 | 100.1410547 | -0.871662682 |
| homeostatic | 9dpa | 33.06124515 | 65.6554783 | 49.35836172 | 0.991301749 |
| homeostatic | 9dpa | 19.59949047 | 29.75927537 | 24.67938292 | 0.586123877 |
| homeostatic | 9dpa | 58.96853102 | 6.344730478 | 32.65663075 | -3.19423029 |
| homeostatic | 9dpa | 18.01526978 | 43.56176358 | 30.78851668 | 1.274848332 |
| homeostatic | 9dpa | 165.2286968 | 113.7804012 | 139.504549 | -0.536638221 |
| homeostatic | 9dpa | 672.6345893 | 424.321554 | 548.4780717 | -0.665943772 |
| homeostatic | 9dpa | 77.13930956 | 53.03914542 | 65.08922749 | -0.551672335 |
| homeostatic | 9dpa | 23.49362833 | 52.4334229 | 37.96352562 | 1.158584699 |
| homeostatic | 9dpa | 9.903478561 | 41.91582829 | 25.90965343 | 2.086882173 |
| homeostatic | 9dpa | 123.9113458 | 73.39358087 | 98.65246336 | -0.753370626 |
| homeostatic | 9dpa | 134.2541847 | 106.3425112 | 120.2983479 | -0.337386438 |
| homeostatic | 9dpa | 97.93193188 | 160.7893281 | 129.36063 | 0.71676524 |
| homeostatic | 9dpa | 215.5460741 | 340.3313687 | 277.9387214 | 0.658717134 |

| | | | | | |
|---|---|---|---|---|---|
| homeostatic | 9dpa | 590.2467197 | 519.0798371 | 554.6632784 | -0.185877921 |
| homeostatic | 9dpa | 335.4192386 | 521.6731332 | 428.5461859 | 0.636707522 |
| homeostatic | 9dpa | 90.98105185 | 15.39824973 | 53.18965079 | -2.55128929 |
| homeostatic | 9dpa | 31.40991667 | 82.55535357 | 56.98263512 | 1.39024084 |
| homeostatic | 9dpa | 50.32684982 | 35.14044312 | 42.73364647 | -0.519471025 |
| homeostatic | 9dpa | 161.9652 | 214.1568301 | 188.0610151 | 0.408153416 |
| homeostatic | 9dpa | 1764.886114 | 2016.103721 | 1890.494918 | 0.193277274 |
| homeostatic | 9dpa | 39.04959151 | 70.90426294 | 54.97692723 | 0.854415979 |
| homeostatic | 9dpa | 76.54777337 | 54.18444293 | 65.36610815 | -0.509919146 |
| homeostatic | 9dpa | 149.2753718 | 84.05563525 | 116.6655035 | -0.822951343 |
| homeostatic | 9dpa | 19.73726743 | 118.6991545 | 69.21821097 | 2.590124538 |
| homeostatic | 9dpa | 36.97419418 | 410.1999356 | 223.5870649 | 3.471861501 |
| homeostatic | 9dpa | 39.62949096 | 59.00319808 | 49.31634452 | 0.576732711 |
| homeostatic | 9dpa | 83.84482502 | 58.17432532 | 71.00957517 | -0.522667545 |
| homeostatic | 9dpa | 72.78196996 | 99.20257112 | 85.99227054 | 0.446239206 |
| homeostatic | 9dpa | 532.4259875 | 623.5050842 | 577.9655358 | 0.226642191 |
| homeostatic | 9dpa | 29.24967622 | 102.5836019 | 65.91663906 | 1.812165127 |
| homeostatic | 9dpa | 3048.223376 | 3353.72943 | 3200.976403 | 0.138144396 |
| homeostatic | 9dpa | 188.0759236 | 147.04405 | 167.5599868 | -0.357720689 |
| homeostatic | 9dpa | 47.45000191 | 33.25214987 | 40.35107589 | -0.494748497 |
| homeostatic | 9dpa | 3767.345332 | 4187.667115 | 3977.506223 | 0.153099454 |
| homeostatic | 9dpa | 116.8213356 | 72.2966335 | 94.55898455 | -0.704029277 |
| homeostatic | 9dpa | 130.7282747 | 207.5119847 | 169.1201297 | 0.666121679 |
| homeostatic | 9dpa | 35.55539796 | 17.14111263 | 26.34825529 | -1.062880452 |
| homeostatic | 9dpa | 47.95104186 | 28.11203289 | 38.03153737 | -0.772450089 |
| homeostatic | 9dpa | 643.0153801 | 472.7024816 | 557.8589308 | -0.445395451 |
| homeostatic | 9dpa | 69.29270704 | 102.9819491 | 86.13732808 | 0.570996256 |
| homeostatic | 9dpa | 27.215931 | 53.49393483 | 40.35493291 | 0.977406321 |
| homeostatic | 9dpa | 921.2592929 | 1110.228021 | 1015.743657 | 0.270862019 |
| homeostatic | 9dpa | 2358.841576 | 2732.33896 | 2545.590268 | 0.213122943 |
| homeostatic | 9dpa | 129.7914386 | 166.4175132 | 148.1044759 | 0.36153947 |
| homeostatic | 9dpa | 509.0615443 | 428.1776177 | 468.619581 | -0.252344323 |
| homeostatic | 9dpa | 4623.228899 | 4038.750993 | 4330.989946 | -0.194672923 |
| homeostatic | 9dpa | 50.06980618 | 72.32819066 | 61.19899842 | 0.522702725 |
| homeostatic | 9dpa | 1762.386969 | 1378.873438 | 1570.630204 | -0.354622249 |
| homeostatic | 9dpa | 210.9049591 | 178.5272612 | 194.7161102 | -0.243039211 |
| homeostatic | 9dpa | 80.21258706 | 59.09944953 | 69.6560183 | -0.430690617 |
| homeostatic | 9dpa | 705.6264263 | 782.4057482 | 744.0160872 | 0.146787572 |
| homeostatic | 9dpa | 477.4442028 | 401.3153896 | 439.3797962 | -0.251610634 |
| homeostatic | 9dpa | 33.78937736 | 123.1375828 | 78.46348009 | 1.863899471 |
| homeostatic | 9dpa | 186.3173784 | 101.0880459 | 143.7027122 | -0.877670067 |
| homeostatic | 9dpa | 54.60843684 | 35.99299698 | 45.30071691 | -0.597389719 |
| homeostatic | 9dpa | 155.5610202 | 51.25394324 | 103.4074817 | -1.605005296 |
| homeostatic | 9dpa | 113.3843922 | 69.77717915 | 91.5807857 | -0.694291951 |
| homeostatic | 9dpa | 223.3490576 | 252.2477547 | 237.7984062 | 0.18244189 |

| | | | | | |
|---|---|---|---|---|---|
| homeostatic | 9dpa | 41.0019947 | 22.71048954 | 31.85624212 | -0.860767208 |
| homeostatic | 9dpa | 72.82999389 | 43.42201504 | 58.12600447 | -0.751034779 |
| homeostatic | 9dpa | 45.73373597 | 5.175964338 | 25.45485015 | -3.115631337 |
| homeostatic | 9dpa | 706.9356073 | 636.5687048 | 671.752156 | -0.154196057 |
| homeostatic | 9dpa | 24.55891885 | 39.86362329 | 32.21127107 | 0.681092503 |
| homeostatic | 9dpa | 32.28404243 | 22.2425598 | 27.26330112 | -0.549141262 |
| homeostatic | 9dpa | 510.1862391 | 396.7002116 | 453.4432254 | -0.364786141 |
| homeostatic | 9dpa | 208.0762955 | 302.0422272 | 255.0592614 | 0.537151086 |
| homeostatic | 9dpa | 156.5776209 | 121.7291099 | 139.1533654 | -0.373093422 |
| homeostatic | 9dpa | 459.9728728 | 406.7820541 | 433.3774635 | -0.177268881 |
| homeostatic | 9dpa | 789.4699745 | 677.8766054 | 733.67329 | -0.217841899 |
| homeostatic | 9dpa | 4488.277175 | 5129.834757 | 4809.055966 | 0.193178432 |
| homeostatic | 9dpa | 21.62127199 | 88.88051419 | 55.25089309 | 2.035362231 |
| homeostatic | 9dpa | 171.8604127 | 244.3362589 | 208.0983358 | 0.503990158 |
| homeostatic | 9dpa | 209.4108886 | 312.9119081 | 261.1613984 | 0.582513753 |
| homeostatic | 9dpa | 538.7880208 | 385.6680084 | 462.2280146 | -0.48240349 |
| homeostatic | 9dpa | 224.7866874 | 198.7478795 | 211.7672834 | -0.184679648 |
| homeostatic | 9dpa | 138.4045723 | 56.27156731 | 97.33806981 | -1.301684346 |
| homeostatic | 9dpa | 255.8690772 | 159.5321922 | 207.7006347 | -0.681761821 |
| homeostatic | 9dpa | 60.29965042 | 44.28871977 | 52.29418509 | -0.443602562 |
| homeostatic | 9dpa | 352.3623185 | 297.6149116 | 324.988615 | -0.242177501 |
| homeostatic | 9dpa | 98.57338892 | 122.6354384 | 110.6044137 | 0.307455851 |
| homeostatic | 9dpa | 52.77787389 | 26.69698666 | 39.73743027 | -0.973683518 |
| homeostatic | 9dpa | 238.6420014 | 212.5670287 | 225.604515 | -0.170454148 |
| homeostatic | 9dpa | 127.9838754 | 228.1238061 | 178.0538408 | 0.832781225 |
| homeostatic | 9dpa | 129.4022496 | 173.8085503 | 151.6054 | 0.427799602 |
| homeostatic | 9dpa | 76.9046111 | 159.8438008 | 118.3742059 | 1.058806383 |
| homeostatic | 9dpa | 151.1404892 | 121.8814646 | 136.5109769 | -0.316416422 |
| homeostatic | 9dpa | 394.4452873 | 293.4665257 | 343.9559065 | -0.426198627 |
| homeostatic | 9dpa | 178.9653389 | 109.3009791 | 144.133159 | -0.709582178 |
| homeostatic | 9dpa | 12.46175592 | 65.72468172 | 39.09321882 | 2.395485508 |
| homeostatic | 9dpa | 130.7867916 | 159.6219332 | 145.2043624 | 0.290062298 |
| homeostatic | 9dpa | 9754.063489 | 11513.8056 | 10633.93455 | 0.239491337 |
| homeostatic | 9dpa | 38.08332126 | 2.003599098 | 20.04346018 | -4.210227852 |
| homeostatic | 9dpa | 182.7395811 | 216.0723656 | 199.4059734 | 0.240887816 |
| homeostatic | 9dpa | 91.75311923 | 153.0932336 | 122.4231764 | 0.740720776 |
| homeostatic | 9dpa | 35.96205309 | 237.9146129 | 136.938333 | 2.726173317 |
| homeostatic | 9dpa | 891.4290335 | 1707.22266 | 1299.325847 | 0.937421473 |
| homeostatic | 9dpa | 1083.723741 | 1213.490823 | 1148.607282 | 0.16429755 |
| homeostatic | 9dpa | 82.6862625 | 127.9219632 | 105.3041129 | 0.623322277 |
| homeostatic | 9dpa | 4074.1066 | 3028.991414 | 3551.549007 | -0.42754346 |
| homeostatic | 9dpa | 76.5153609 | 135.7042103 | 106.1097856 | 0.823392476 |
| homeostatic | 9dpa | 18.18353673 | 32.96800245 | 25.57576959 | 0.868010768 |
| homeostatic | 9dpa | 907.3400937 | 1060.927701 | 984.1338971 | 0.225777229 |
| homeostatic | 9dpa | 216.6529653 | 354.5515406 | 285.602253 | 0.710962387 |

| | | | | | |
|---|---|---|---|---|---|
| homeostatic | 9dpa | 18.30898531 | 36.6933189 | 27.5011521 | 1.009436385 |
| homeostatic | 9dpa | 93.52443712 | 76.94023863 | 85.23233788 | -0.297489091 |
| homeostatic | 9dpa | 206.5549519 | 173.591002 | 190.072977 | -0.251062046 |
| homeostatic | 9dpa | 102.7970513 | 78.4389963 | 90.61802379 | -0.377777106 |
| homeostatic | 9dpa | 28.83027355 | 19.9317707 | 24.38102212 | -0.549306736 |
| homeostatic | 9dpa | 15.82740778 | 49.58126643 | 32.70433711 | 1.645972774 |
| homeostatic | 9dpa | 111.8154648 | 137.0718149 | 124.4436399 | 0.285741522 |
| homeostatic | 9dpa | 118.1910736 | 86.39666391 | 102.2938688 | -0.440354037 |
| homeostatic | 9dpa | 420.6005799 | 208.3065692 | 314.4535746 | -1.016073294 |
| homeostatic | 9dpa | 34.76625249 | 52.90936039 | 43.83780644 | 0.61274229 |
| homeostatic | 9dpa | 118.8366575 | 72.44696044 | 95.64180895 | -0.706282999 |
| homeostatic | 9dpa | 69.40636789 | 101.5111951 | 85.4587815 | 0.553507592 |
| homeostatic | 9dpa | 120.0537061 | 79.20471639 | 99.62921126 | -0.595576509 |
| homeostatic | 9dpa | 120.0537061 | 79.20471639 | 99.62921126 | -0.595576509 |
| homeostatic | 9dpa | 120.0537061 | 79.20471639 | 99.62921126 | -0.595576509 |
| homeostatic | 9dpa | 470.0874132 | 530.825957 | 500.4566851 | 0.174937601 |
| homeostatic | 9dpa | 58.20722017 | 44.47614173 | 51.34168095 | -0.39295882 |
| homeostatic | 9dpa | 1488.550739 | 1341.87665 | 1415.213695 | -0.147906716 |
| homeostatic | 9dpa | 71.61399314 | 53.88687553 | 62.75043433 | -0.423074072 |
| homeostatic | 9dpa | 57074.85304 | 52196.02489 | 54635.43896 | -0.128862544 |
| homeostatic | 9dpa | 65.96064146 | 21.68728574 | 43.8239636 | -1.600686617 |
| homeostatic | 9dpa | 66.05251607 | 51.79521635 | 58.92386621 | -0.341885463 |
| homeostatic | 9dpa | 74.97064876 | 51.04939999 | 63.01002437 | -0.538975264 |
| homeostatic | 9dpa | 3.328011923 | 71.985896 | 37.65695396 | 4.439354749 |
| homeostatic | 9dpa | 256.1166234 | 225.0545892 | 240.5856063 | -0.179600974 |
| homeostatic | 9dpa | 7729.738296 | 9089.601012 | 8409.669654 | 0.233753815 |
| homeostatic | 9dpa | 23.51224652 | 55.81723763 | 39.66474208 | 1.254679883 |
| homeostatic | 9dpa | 794.4692553 | 935.5161188 | 864.9926871 | 0.234098517 |
| homeostatic | 9dpa | 68.80385387 | 111.2994513 | 90.05165259 | 0.69723253 |
| homeostatic | 9dpa | 15.71776851 | 33.03821783 | 24.37799317 | 1.060205393 |
| homeostatic | 9dpa | 102.966276 | 78.49939756 | 90.73283676 | -0.402348434 |
| homeostatic | 9dpa | 155.9911832 | 84.99169822 | 120.4914407 | -0.876445619 |
| homeostatic | 9dpa | 27.82129674 | 13.88419851 | 20.85274762 | -1.014049822 |
| homeostatic | 9dpa | 72.20493689 | 52.50518182 | 62.35505935 | -0.455960897 |
| homeostatic | 9dpa | 1944.238436 | 2222.257477 | 2083.247957 | 0.193707593 |
| homeostatic | 9dpa | 104.6983192 | 82.47705503 | 93.58768714 | -0.360905598 |
| homeostatic | 9dpa | 719.2908735 | 531.4615153 | 625.3761944 | -0.436659015 |
| homeostatic | 9dpa | 626.6976215 | 459.8507738 | 543.2741976 | -0.446020636 |
| homeostatic | 9dpa | 41.41075253 | 276.9061366 | 159.1584446 | 2.742273747 |
| homeostatic | 9dpa | 76.18668606 | 55.21174848 | 65.69921727 | -0.469983432 |
| homeostatic | 9dpa | 13.58505342 | 30.31973714 | 21.95239528 | 1.161535014 |
| homeostatic | 9dpa | 122.6991929 | 103.4978779 | 113.0985354 | -0.23656129 |
| homeostatic | 9dpa | 43.28372916 | 25.0065191 | 34.14512413 | -0.794932242 |
| homeostatic | 9dpa | 28.76645408 | 43.16985736 | 35.96815572 | 0.605887981 |
| homeostatic | 9dpa | 67.99913263 | 94.64216994 | 81.32065128 | 0.469793422 |

| | | | | | |
|---|---|---|---|---|---|
| homeostatic | 9dpa | 47.47308875 | 63.84283032 | 55.65795953 | 0.41450027 |
| homeostatic | 9dpa | 177.7884357 | 203.330803 | 190.5596193 | 0.198445717 |
| homeostatic | 9dpa | 130.9553708 | 96.15992641 | 113.5576486 | -0.457347692 |
| homeostatic | 9dpa | 147.7304734 | 110.8062587 | 129.2683661 | -0.409403389 |
| homeostatic | 9dpa | 11069.4924 | 10260.74842 | 10665.12041 | -0.109760687 |
| homeostatic | 9dpa | 576.1993648 | 884.0649046 | 730.1321347 | 0.617970802 |
| homeostatic | 9dpa | 74.11460038 | 141.4571316 | 107.785866 | 0.927089958 |
| homeostatic | 9dpa | 39.93037658 | 20.64317463 | 30.2867756 | -0.969529911 |
| homeostatic | 9dpa | 1879.793584 | 2172.413365 | 2026.103474 | 0.208894996 |
| homeostatic | 9dpa | 15.19230272 | 51.49771179 | 33.34500726 | 1.753977922 |
| homeostatic | 9dpa | 43.24334364 | 58.18135677 | 50.71235021 | 0.435093876 |
| homeostatic | 9dpa | 59.69233924 | 22.22812998 | 40.96023461 | -1.419034738 |
| homeostatic | 9dpa | 685.9082731 | 592.7921897 | 639.3502314 | -0.20743779 |
| homeostatic | 9dpa | 144.9929881 | 24.10080478 | 84.54689643 | -2.590730756 |
| homeostatic | 9dpa | 153.9819856 | 251.0843221 | 202.5331538 | 0.703172064 |
| homeostatic | 9dpa | 65.64776018 | 238.0552071 | 151.8514836 | 1.859535861 |
| homeostatic | 9dpa | 1088.682196 | 906.5016629 | 997.5919295 | -0.265168622 |
| homeostatic | 9dpa | 2968.575404 | 3546.30777 | 3257.441587 | 0.256511238 |
| homeostatic | 9dpa | 265.4976284 | 198.8097514 | 232.1536899 | -0.419045678 |
| homeostatic | 9dpa | 230.70894 | 163.7158883 | 197.2124141 | -0.501228619 |
| homeostatic | 9dpa | 271.6140984 | 234.6736469 | 253.1438727 | -0.21671194 |
| homeostatic | 9dpa | 7.215973596 | 65.45815054 | 36.33706207 | 3.172761862 |
| homeostatic | 9dpa | 6511.993961 | 7515.458377 | 7013.726169 | 0.207191746 |
| homeostatic | 9dpa | 40.53801144 | 17.97146598 | 29.25473871 | -1.164934163 |
| homeostatic | 9dpa | 92.15794785 | 45.42324815 | 68.790598 | -1.016218164 |
| homeostatic | 9dpa | 569.7062904 | 655.0064041 | 612.3563473 | 0.205636189 |
| homeostatic | 9dpa | 54.67300964 | 26.7139662 | 40.69348792 | -1.036498335 |
| homeostatic | 9dpa | 31.40245723 | 14.23949223 | 22.82097473 | -1.127131368 |
| homeostatic | 9dpa | 242.1958115 | 203.8729176 | 223.0343646 | -0.253224513 |
| homeostatic | 9dpa | 314.8869197 | 77.54047814 | 196.2136989 | -2.022850716 |
| homeostatic | 9dpa | 280.453689 | 331.8130844 | 306.1333867 | 0.235937113 |
| homeostatic | 9dpa | 393.247248 | 318.8224529 | 356.0348504 | -0.302759799 |
| homeostatic | 9dpa | 393.247248 | 318.8224529 | 356.0348504 | -0.302759799 |
| homeostatic | 9dpa | 372.9475266 | 434.1153976 | 403.5314621 | 0.216899188 |
| homeostatic | 9dpa | 2885.648554 | 3130.350368 | 3007.999461 | 0.11628038 |
| homeostatic | 9dpa | 569.2946966 | 458.6093051 | 513.9520008 | -0.310210692 |
| homeostatic | 9dpa | 22.54647916 | 59.72021649 | 41.13334783 | 1.401095282 |
| homeostatic | 9dpa | 261.5754056 | 358.3520299 | 309.9637177 | 0.450696077 |
| homeostatic | 9dpa | 11.12736286 | 39.22856527 | 25.17796407 | 1.816292305 |
| homeostatic | 9dpa | 371.3295623 | 516.2061513 | 443.7678568 | 0.475407078 |
| homeostatic | 9dpa | 771.4977376 | 976.6305358 | 874.0641367 | 0.340006461 |
| homeostatic | 9dpa | 5567.261805 | 6071.59175 | 5819.426778 | 0.124648752 |
| homeostatic | 9dpa | 130.9241501 | 100.1452167 | 115.5346834 | -0.38544035 |
| homeostatic | 9dpa | 30.81866778 | 58.4453913 | 44.63202954 | 0.92318415 |
| homeostatic | 9dpa | 375.3757901 | 279.219327 | 327.2975585 | -0.426082487 |

| | | | | | |
|---|---|---|---|---|---|
| homeostatic | 9dpa | 337.0699379 | 460.3482008 | 398.7090694 | 0.44785518 |
| homeostatic | 9dpa | 270.6558702 | 229.4202552 | 250.0380627 | -0.242307934 |
| homeostatic | 9dpa | 68.58557446 | 50.4783598 | 59.53196713 | -0.438800428 |
| homeostatic | 9dpa | 38.58693735 | 24.57299967 | 31.57996851 | -0.670508567 |
| homeostatic | 9dpa | 656.1831467 | 487.6490804 | 571.9161135 | -0.430762145 |
| homeostatic | 9dpa | 2860.182367 | 1823.937817 | 2342.060092 | -0.649470392 |
| homeostatic | 9dpa | 156.8363069 | 198.6525582 | 177.7444325 | 0.346420224 |
| homeostatic | 9dpa | 243.5594865 | 275.4704263 | 259.5149564 | 0.183755289 |
| homeostatic | 9dpa | 66.96479173 | 35.27457648 | 51.1196841 | -0.927356298 |
| homeostatic | 9dpa | 12.21206857 | 121.6590971 | 66.93558282 | 3.315980539 |
| homeostatic | 9dpa | 3494.826569 | 3925.612024 | 3710.219297 | 0.167796919 |
| homeostatic | 9dpa | 268.2522022 | 323.0501258 | 295.651164 | 0.271211552 |
| homeostatic | 9dpa | 228.2541466 | 144.1357694 | 186.194958 | -0.666124404 |
| homeostatic | 9dpa | 1100.4106 | 976.7683154 | 1038.589458 | -0.168667816 |
| homeostatic | 9dpa | 82.55120391 | 22.74426812 | 52.64773601 | -1.859564071 |
| homeostatic | 9dpa | 52.87710815 | 35.42491603 | 44.15101209 | -0.585842055 |
| homeostatic | 9dpa | 79.44695326 | 55.6210654 | 67.53400933 | -0.525424746 |
| homeostatic | 9dpa | 30.35969156 | 8.647643519 | 19.50366754 | -1.828916361 |
| homeostatic | 9dpa | 91.59896284 | 67.38091254 | 79.48993769 | -0.440203337 |
| homeostatic | 9dpa | 369.1886289 | 415.6442781 | 392.4164535 | 0.177842242 |
| homeostatic | 9dpa | 374.5725729 | 448.8496757 | 411.7111243 | 0.263971965 |
| homeostatic | 9dpa | 790.9346557 | 929.1700235 | 860.0523396 | 0.233393812 |
| homeostatic | 9dpa | 11.80345417 | 78.49992298 | 45.15168857 | 2.731296368 |
| homeostatic | 9dpa | 26.07960413 | 13.83132153 | 19.95546283 | -0.898371697 |
| homeostatic | 9dpa | 485.6433262 | 585.4660752 | 535.5547007 | 0.267856921 |
| homeostatic | 9dpa | 49.66602461 | 28.09420915 | 38.88011688 | -0.818000182 |
| homeostatic | 9dpa | 115.99264 | 92.47988501 | 104.2362625 | -0.331397419 |
| homeostatic | 9dpa | 109.1095769 | 90.14489198 | 99.62723444 | -0.284247596 |
| homeostatic | 9dpa | 325.696988 | 267.1321159 | 296.4145519 | -0.286857767 |
| homeostatic | 9dpa | 222.4456272 | 196.1873326 | 209.3164799 | -0.182121113 |
| homeostatic | 9dpa | 1164.844494 | 1050.195868 | 1107.520181 | -0.148990592 |
| homeostatic | 9dpa | 77.0998693 | 45.82287246 | 61.46137088 | -0.762662713 |
| homeostatic | 9dpa | 522.3662992 | 477.2646828 | 499.815491 | -0.135060949 |
| homeostatic | 9dpa | 121.6779344 | 242.2815021 | 181.9797182 | 0.992299414 |
| homeostatic | 9dpa | 40.50854023 | 15.21070909 | 27.85962466 | -1.434975601 |
| homeostatic | 9dpa | 170.7629847 | 111.6374298 | 141.2002072 | -0.608857532 |
| homeostatic | 9dpa | 1074.3526 | 1292.021354 | 1183.186977 | 0.265998063 |
| homeostatic | 9dpa | 106.7397751 | 72.81221673 | 89.77599592 | -0.551771504 |
| homeostatic | 9dpa | 146.3000579 | 279.2546786 | 212.7773683 | 0.932557663 |
| homeostatic | 9dpa | 390.6451023 | 234.0703264 | 312.3577143 | -0.741949985 |
| homeostatic | 9dpa | 406.8760701 | 328.9820051 | 367.9290376 | -0.307653589 |
| homeostatic | 9dpa | 75.72442435 | 32.37058134 | 54.04750284 | -1.21704089 |
| homeostatic | 9dpa | 84.87981569 | 62.83927375 | 73.85954472 | -0.422372657 |
| homeostatic | 9dpa | 126.1495254 | 161.308541 | 143.7290332 | 0.360831163 |
| homeostatic | 9dpa | 9.063274705 | 31.22490574 | 20.14409022 | 1.786320719 |

| | | | | | |
|---|---|---|---|---|---|
| homeostatic | 9dpa | 108.507329 | 65.18326741 | 86.84529823 | -0.735769385 |
| homeostatic | 9dpa | 252.0864552 | 149.5031431 | 200.7947992 | -0.750359891 |
| homeostatic | 9dpa | 20.20556945 | 78.33511639 | 49.27034292 | 1.952330754 |
| homeostatic | 9dpa | 29.67091141 | 12.41158976 | 21.04125059 | -1.281668417 |
| homeostatic | 9dpa | 61.12480264 | 78.02041934 | 69.57261099 | 0.352071984 |
| homeostatic | 9dpa | 165.9956985 | 332.1980241 | 249.0968613 | 1.001468889 |
| homeostatic | 9dpa | 2255.146272 | 1855.840476 | 2055.493374 | -0.280658777 |
| homeostatic | 9dpa | 430.1013283 | 506.5447332 | 468.3230308 | 0.241275282 |
| homeostatic | 9dpa | 39.12431304 | 10.7810623 | 24.95268767 | -1.848257736 |
| homeostatic | 9dpa | 183.8587964 | 221.83593 | 202.8473632 | 0.263370732 |
| homeostatic | 9dpa | 459.6921321 | 840.0248907 | 649.8585114 | 0.869021321 |
| homeostatic | 9dpa | 117.4776775 | 1263.209973 | 690.343825 | 3.426705291 |
| homeostatic | 9dpa | 125.1496179 | 74.22118605 | 99.68540198 | -0.759238556 |
| homeostatic | 9dpa | 663.4876062 | 561.7002609 | 612.5939335 | -0.238477155 |
| homeostatic | 9dpa | 106.2456533 | 134.2433873 | 120.2445203 | 0.342152302 |
| homeostatic | 9dpa | 334.2945869 | 255.9706556 | 295.1326213 | -0.383277461 |
| homeostatic | 9dpa | 327.6490381 | 402.162326 | 364.9056821 | 0.296375884 |
| homeostatic | 9dpa | 222.9548648 | 75.98134902 | 149.4681069 | -1.554391407 |
| homeostatic | 9dpa | 36.924723 | 72.05138843 | 54.48805572 | 0.960885099 |
| homeostatic | 9dpa | 991.373402 | 1496.350083 | 1243.861743 | 0.593632882 |
| homeostatic | 9dpa | 1093.05405 | 924.540734 | 1008.797392 | -0.242661598 |
| homeostatic | 9dpa | 31.07622661 | 16.97580926 | 24.02601793 | -0.87917914 |
| homeostatic | 9dpa | 2.685827866 | 30.83606938 | 16.76094862 | 3.527389855 |
| homeostatic | 9dpa | 301.451403 | 339.310835 | 320.381119 | 0.17102602 |
| homeostatic | 9dpa | 94.1114924 | 111.3464914 | 102.7289919 | 0.241686392 |
| homeostatic | 9dpa | 34.73451128 | 20.48049242 | 27.60750185 | -0.772140077 |
| homeostatic | 9dpa | 5.980163204 | 40.03491569 | 23.00753945 | 2.743490605 |
| homeostatic | 9dpa | 38.12706645 | 18.24368465 | 28.18537555 | -1.062362095 |
| homeostatic | 9dpa | 197.6811982 | 237.0774706 | 217.3793344 | 0.264250104 |
| homeostatic | 9dpa | 48.54971092 | 111.12942 | 79.83956546 | 1.195527909 |
| homeostatic | 9dpa | 212.4563329 | 187.0041207 | 199.7302268 | -0.180913622 |
| homeostatic | 9dpa | 4010.807652 | 3625.585438 | 3818.196545 | -0.144650331 |
| homeostatic | 9dpa | 813.95461 | 984.0642334 | 899.0094217 | 0.273301137 |
| homeostatic | 9dpa | 742.5898496 | 606.045002 | 674.3174258 | -0.295443521 |
| homeostatic | 9dpa | 87.58682699 | 50.7170982 | 69.1519626 | -0.784258609 |
| homeostatic | 9dpa | 79.09494096 | 55.50503544 | 67.2999882 | -0.517706849 |
| homeostatic | 9dpa | 107.106418 | 73.43828555 | 90.27235177 | -0.54726756 |
| homeostatic | 9dpa | 126.335888 | 174.573168 | 150.454528 | 0.460465774 |
| homeostatic | 9dpa | 811.1877493 | 700.7999351 | 755.9938422 | -0.212836669 |
| homeostatic | 9dpa | 1044.301424 | 1259.738073 | 1152.019749 | 0.269648132 |
| homeostatic | 9dpa | 77.16902326 | 100.2471402 | 88.70808171 | 0.373651438 |
| homeostatic | 9dpa | 1063.896015 | 1170.67679 | 1117.286403 | 0.138369536 |
| homeostatic | 9dpa | 32.57609464 | 12.54641794 | 22.56125629 | -1.40255558 |
| homeostatic | 9dpa | 99.50230381 | 346.4724339 | 222.9873689 | 1.799439115 |
| homeostatic | 9dpa | 238.2787967 | 91.51530569 | 164.8970512 | -1.383022952 |

| | | | | | |
|---|---|---|---|---|---|
| homeostatic | 9dpa | 33.28896359 | 3.225664323 | 18.25731396 | -3.350234742 |
| homeostatic | 9dpa | 983.0129035 | 1100.137545 | 1041.575224 | 0.164495436 |
| homeostatic | 9dpa | 90.03525327 | 9.167946242 | 49.60159976 | -3.308100568 |
| homeostatic | 9dpa | 79.81664678 | 53.4781864 | 66.64741659 | -0.58103147 |
| homeostatic | 9dpa | 4516.945731 | 3553.489101 | 4035.217416 | -0.346027681 |
| homeostatic | 9dpa | 2525.907232 | 2904.533813 | 2715.220522 | 0.201246651 |
| homeostatic | 9dpa | 202.5765533 | 83.67538132 | 143.1259673 | -1.274966252 |
| homeostatic | 9dpa | 86.87616983 | 153.3741397 | 120.1251547 | 0.817083532 |
| homeostatic | 9dpa | 199.924617 | 146.7263323 | 173.3254746 | -0.448829002 |
| homeostatic | 9dpa | 134.944768 | 113.7595023 | 124.3521352 | -0.239798908 |
| homeostatic | 9dpa | 98.11553876 | 58.54931212 | 78.33242544 | -0.742745466 |
| homeostatic | 9dpa | 200.1160513 | 31.57783048 | 115.8469409 | -2.66095735 |
| homeostatic | 9dpa | 125.3870822 | 159.8465063 | 142.6167943 | 0.353550725 |
| homeostatic | 9dpa | 37.53900285 | 10.37367525 | 23.95633905 | -1.829288533 |
| homeostatic | 9dpa | 209.4445861 | 299.1103155 | 254.2774508 | 0.512239347 |
| homeostatic | 9dpa | 195.0112574 | 166.1974232 | 180.6043403 | -0.228772262 |
| homeostatic | 9dpa | 43.40823248 | 22.70611137 | 33.05717193 | -0.914229053 |
| homeostatic | 9dpa | 585.2253127 | 692.3506924 | 638.7880026 | 0.243960579 |
| homeostatic | 9dpa | 937.2971569 | 841.876777 | 889.5869669 | -0.155541766 |
| homeostatic | 9dpa | 359.272434 | 197.8220572 | 278.5472456 | -0.861652232 |
| homeostatic | 9dpa | 92.73658119 | 111.7154778 | 102.2260295 | 0.261943264 |
| homeostatic | 9dpa | 48.22617383 | 18.01972051 | 33.12294717 | -1.419749086 |
| homeostatic | 9dpa | 138.8618137 | 84.25703695 | 111.5594253 | -0.718837367 |
| homeostatic | 9dpa | 134.9478984 | 109.4868517 | 122.217375 | -0.310171289 |
| homeostatic | 9dpa | 171.1372175 | 280.3114963 | 225.7243569 | 0.713286983 |
| homeostatic | 9dpa | 217.1479482 | 246.1861157 | 231.6670319 | 0.186246295 |
| homeostatic | 9dpa | 776.0063897 | 630.8898913 | 703.4481405 | -0.300190339 |
| homeostatic | 9dpa | 157.0310024 | 127.2433127 | 142.1371576 | -0.309495118 |
| homeostatic | 9dpa | 2490.57629 | 2850.796887 | 2670.686589 | 0.195390931 |
| homeostatic | 9dpa | 469.3567152 | 284.3706432 | 376.8636792 | -0.721319255 |
| homeostatic | 9dpa | 42.11631657 | 30.0026197 | 36.05946813 | -0.489216556 |
| homeostatic | 9dpa | 6.656023847 | 61.38346051 | 34.01974218 | 3.209011627 |
| homeostatic | 9dpa | 118.9499311 | 98.68283776 | 108.8163844 | -0.261157996 |
| homeostatic | 9dpa | 171.9979014 | 220.973199 | 196.4855502 | 0.367721736 |
| homeostatic | 9dpa | 164.5797423 | 123.7400662 | 144.1599042 | -0.416251156 |
| homeostatic | 9dpa | 57.2410188 | 43.96689796 | 50.60395838 | -0.398195713 |
| homeostatic | 9dpa | 1190.353647 | 834.5903194 | 1012.471983 | -0.513176195 |
| homeostatic | 9dpa | 45.28880967 | 5.076180342 | 25.182495 | -3.162301253 |
| homeostatic | 9dpa | 156.8240682 | 108.9885428 | 132.9063055 | -0.520402782 |
| homeostatic | 9dpa | 49.09491411 | 31.73839089 | 40.4166525 | -0.645129497 |
| homeostatic | 9dpa | 48.64219663 | 34.642259 | 41.64222781 | -0.481318217 |
| homeostatic | 9dpa | 158.8661422 | 133.1842283 | 146.0251853 | -0.25334282 |
| homeostatic | 9dpa | 17.86745483 | 46.18957368 | 32.02851426 | 1.363282994 |
| homeostatic | 9dpa | 680.2589619 | 579.9577273 | 630.1083446 | -0.231542223 |
| homeostatic | 9dpa | 21.91858904 | 1.181207244 | 11.54989814 | -4.211327921 |

| | | | | | |
|---|---|---|---|---|---|
| homeostatic | 9dpa | 20.08525248 | 39.17564799 | 29.63045023 | 0.946359366 |
| homeostatic | 9dpa | 99.71393034 | 45.36418706 | 72.5390587 | -1.137648524 |
| homeostatic | 9dpa | 556.5511727 | 616.5622811 | 586.5567269 | 0.146169374 |
| homeostatic | 9dpa | 144.2299848 | 187.5464089 | 165.8881969 | 0.37308635 |
| homeostatic | 9dpa | 72.74202876 | 129.1636453 | 100.952837 | 0.825943762 |
| homeostatic | 9dpa | 200.5806077 | 139.5541026 | 170.0673552 | -0.528270555 |
| homeostatic | 9dpa | 341.2413791 | 389.8608421 | 365.5511106 | 0.19383692 |
| homeostatic | 9dpa | 298.1124188 | 378.8608112 | 338.486615 | 0.34333572 |
| homeostatic | 9dpa | 180.1389286 | 77.56660222 | 128.8527654 | -1.214559958 |
| homeostatic | 9dpa | 1899.957526 | 2393.589541 | 2146.773534 | 0.333609559 |
| homeostatic | 9dpa | 176.7380599 | 126.175156 | 151.4566079 | -0.486813635 |
| homeostatic | 9dpa | 394.6690818 | 452.7484948 | 423.7087883 | 0.193249491 |
| homeostatic | 9dpa | 92.75128571 | 123.2833845 | 108.0173351 | 0.40229196 |
| homeostatic | 9dpa | 130.7786156 | 185.9069656 | 158.3427906 | 0.504965813 |
| homeostatic | 9dpa | 40.42520218 | 4.675064563 | 22.55013337 | -3.082145864 |
| homeostatic | 9dpa | 312.2443037 | 245.2907651 | 278.7675344 | -0.349899705 |
| homeostatic | 9dpa | 452.4963569 | 302.817553 | 377.6569549 | -0.578821634 |
| homeostatic | 9dpa | 1087.612062 | 746.0891953 | 916.8506287 | -0.544153093 |
| homeostatic | 9dpa | 302.3135127 | 191.0372927 | 246.6754027 | -0.66279538 |
| homeostatic | 9dpa | 224.475998 | 328.5254641 | 276.500731 | 0.547499596 |
| homeostatic | 9dpa | 413.3072264 | 339.520315 | 376.4137707 | -0.288242589 |
| homeostatic | 9dpa | 372.1244132 | 258.8156141 | 315.4700136 | -0.527215276 |
| homeostatic | 9dpa | 339.3968302 | 276.4506006 | 307.9237154 | -0.296453489 |
| homeostatic | 9dpa | 190.7510983 | 163.1677867 | 176.9594425 | -0.228437105 |
| homeostatic | 9dpa | 82.84343845 | 15.44801415 | 49.1457263 | -2.415448312 |
| homeostatic | 9dpa | 40.50590887 | 89.67926753 | 65.0925882 | 1.147343302 |
| homeostatic | 9dpa | 40.17186934 | 60.87141705 | 50.52164319 | 0.606732974 |
| homeostatic | 9dpa | 17.5837243 | 102.4013155 | 59.99251988 | 2.542108542 |
| homeostatic | 9dpa | 279.4140451 | 224.5765584 | 251.9953018 | -0.308851315 |
| homeostatic | 9dpa | 378.721567 | 319.1612859 | 348.9414265 | -0.252119537 |
| homeostatic | 9dpa | 3395.139691 | 4160.492549 | 3777.81612 | 0.293791692 |
| homeostatic | 9dpa | 13260.74117 | 10819.07624 | 12039.9087 | -0.293679767 |
| homeostatic | 9dpa | 176.443187 | 210.8202003 | 193.6316937 | 0.261659038 |
| homeostatic | 9dpa | 188.8508079 | 128.572247 | 158.7115275 | -0.556145496 |
| homeostatic | 9dpa | 750.6618486 | 656.2004751 | 703.4311618 | -0.197729542 |
| homeostatic | 9dpa | 41.24878982 | 19.3877764 | 30.31828311 | -1.086701951 |
| homeostatic | 9dpa | 401.7569488 | 540.4466184 | 471.1017836 | 0.42654303 |
| homeostatic | 9dpa | 3486.102817 | 3069.829018 | 3277.965917 | -0.183126279 |
| homeostatic | 9dpa | 9143.714299 | 10279.30219 | 9711.508242 | 0.169260461 |
| homeostatic | 9dpa | 431.4605086 | 363.0297093 | 397.245109 | -0.251276423 |
| homeostatic | 9dpa | 694.6764158 | 1066.758643 | 880.7175294 | 0.619440636 |
| homeostatic | 9dpa | 1049.514227 | 1135.658794 | 1092.58651 | 0.114461857 |
| homeostatic | 9dpa | 21.9627547 | 34.6298179 | 28.2962863 | 0.662464425 |
| homeostatic | 9dpa | 217.2790747 | 154.6650308 | 185.9720527 | -0.491229801 |
| homeostatic | 9dpa | 90.29612731 | 131.8126436 | 111.0543854 | 0.543353731 |

| | | | | | |
|---|---|---|---|---|---|
| homeostatic | 9dpa | 407.9581869 | 483.9047115 | 445.9314492 | 0.242000132 |
| homeostatic | 9dpa | 65.65140743 | 48.96326733 | 57.30733738 | -0.431483724 |
| homeostatic | 9dpa | 37.70356802 | 22.20440487 | 29.95398645 | -0.754936065 |
| homeostatic | 9dpa | 81.32136248 | 158.364259 | 119.8428107 | 0.963851482 |
| homeostatic | 9dpa | 424.2738663 | 366.7045178 | 395.489192 | -0.21295412 |
| homeostatic | 9dpa | 113.7010662 | 78.62957839 | 96.16532228 | -0.538069313 |
| homeostatic | 9dpa | 13.20184225 | 32.51772429 | 22.85978327 | 1.295088686 |
| homeostatic | 9dpa | 71.803178 | 45.23431589 | 58.51874694 | -0.657967014 |
| homeostatic | 9dpa | 197.2769384 | 33.02895254 | 115.1529455 | -2.578651439 |
| homeostatic | 9dpa | 3.377806201 | 32.26814224 | 17.82297422 | 3.255696261 |
| homeostatic | 9dpa | 1318.076795 | 1619.822889 | 1468.949842 | 0.298734996 |
| homeostatic | 9dpa | 67.96694887 | 51.10882237 | 59.53788562 | -0.420871773 |
| homeostatic | 9dpa | 247.9859452 | 207.2321297 | 227.6090374 | -0.254290894 |
| homeostatic | 9dpa | 12.07025545 | 57.68692176 | 34.8785886 | 2.262948783 |
| homeostatic | 9dpa | 62.14909943 | 44.98602984 | 53.56756464 | -0.482244426 |
| homeostatic | 9dpa | 549.7744205 | 610.7049077 | 580.2396641 | 0.153705611 |
| homeostatic | 9dpa | 34.84635274 | 3.292798963 | 19.06957585 | -3.403364451 |
| homeostatic | 9dpa | 84.05270183 | 58.57531777 | 71.3140098 | -0.525075182 |
| homeostatic | 9dpa | 37.35215146 | 23.2910935 | 30.32162248 | -0.677413893 |
| homeostatic | 9dpa | 81.49959902 | 30.25530274 | 55.87745088 | -1.436581235 |
| homeostatic | 9dpa | 155.3065728 | 113.1804709 | 134.2435219 | -0.456859175 |
| homeostatic | 9dpa | 43.66243045 | 7.646041718 | 25.65423608 | -2.512692858 |
| homeostatic | 9dpa | 6.450365164 | 25.59458056 | 16.02247286 | 1.990039692 |
| homeostatic | 9dpa | 111.5685879 | 49.44773427 | 80.50816106 | -1.170477779 |
| homeostatic | 9dpa | 169.0827279 | 127.5859619 | 148.3343449 | -0.409053159 |
| homeostatic | 9dpa | 53.59619338 | 192.6788494 | 123.1375214 | 1.845727209 |
| homeostatic | 9dpa | 80.7707498 | 64.22638546 | 72.49856763 | -0.344653241 |
| homeostatic | 9dpa | 21.31928069 | 34.20639807 | 27.76283938 | 0.679223707 |
| homeostatic | 9dpa | 199.3837001 | 225.1530786 | 212.2683893 | 0.179663604 |
| homeostatic | 9dpa | 15.8535013 | 38.79005435 | 27.32177782 | 1.296043174 |
| homeostatic | 9dpa | 331.8335985 | 186.2443125 | 259.0389555 | -0.833938522 |
| homeostatic | 9dpa | 110.5214607 | 93.14331407 | 101.8323874 | -0.247951788 |
| homeostatic | 9dpa | 58.7246365 | 94.06317926 | 76.39390788 | 0.68032029 |
| homeostatic | 9dpa | 46.71874657 | 31.83123581 | 39.27499119 | -0.551913889 |
| homeostatic | 9dpa | 207.2858501 | 161.0046479 | 184.145249 | -0.363210884 |
| homeostatic | 9dpa | 142.4136612 | 253.5487342 | 197.9811977 | 0.833788349 |
| homeostatic | 9dpa | 240.3689998 | 185.2520194 | 212.8105096 | -0.377755098 |
| homeostatic | 9dpa | 57.55147884 | 36.24253209 | 46.89700546 | -0.677133705 |
| homeostatic | 9dpa | 320.99399 | 386.7827299 | 353.8883599 | 0.268890275 |
| homeostatic | 9dpa | 141.6911345 | 118.4532323 | 130.0721834 | -0.265772445 |
| homeostatic | 9dpa | 39.04819605 | 13.03334395 | 26.04077 | -1.567589292 |
| homeostatic | 9dpa | 47.34386155 | 32.26235885 | 39.8031102 | -0.545873597 |
| homeostatic | 9dpa | 260.3914236 | 343.1571048 | 301.7742642 | 0.400012018 |
| homeostatic | 9dpa | 817.2013353 | 735.3023579 | 776.2518466 | -0.150774371 |
| homeostatic | 9dpa | 380.8781973 | 412.9480221 | 396.9131097 | 0.119570817 |

| | | | | | |
|---|---|---|---|---|---|
| homeostatic | 9dpa | 997.3451473 | 1453.825545 | 1225.585346 | 0.543235332 |
| homeostatic | 9dpa | 154.3500536 | 101.0392636 | 127.6946586 | -0.607934587 |
| homeostatic | 9dpa | 987.0244174 | 1161.427807 | 1074.226112 | 0.236745227 |
| homeostatic | 9dpa | 125.8623803 | 227.3955499 | 176.6289651 | 0.851785892 |
| homeostatic | 9dpa | 52.3702115 | 16.76209622 | 34.56615386 | -1.637558257 |
| homeostatic | 9dpa | 198.0720697 | 239.5672041 | 218.8196369 | 0.274302207 |
| homeostatic | 9dpa | 39.36139296 | 22.91690919 | 31.13915108 | -0.79024345 |
| homeostatic | 9dpa | 58.57150172 | 15.39063197 | 36.98106685 | -1.921530448 |
| homeostatic | 9dpa | 106.3993665 | 158.6206316 | 132.5099991 | 0.576570389 |
| homeostatic | 9dpa | 208.3247636 | 65.677771 | 137.0012673 | -1.66298044 |
| homeostatic | 9dpa | 2785.104706 | 2979.258342 | 2882.181524 | 0.098347324 |
| homeostatic | 9dpa | 1075.878852 | 1202.19031 | 1139.034581 | 0.160267945 |
| homeostatic | 9dpa | 215.9184968 | 142.2247321 | 179.0716145 | -0.604371254 |
| homeostatic | 9dpa | 212.8736903 | 291.128606 | 252.0011482 | 0.448231036 |
| homeostatic | 9dpa | 89.79501389 | 56.77241124 | 73.28371257 | -0.671084933 |
| homeostatic | 9dpa | 475.494116 | 282.1423219 | 378.818219 | -0.752960468 |
| homeostatic | 9dpa | 8.137845583 | 28.44362851 | 18.29073705 | 1.799132605 |
| homeostatic | 9dpa | 1813.240223 | 2005.131966 | 1909.186095 | 0.144009864 |
| homeostatic | 9dpa | 40.48284304 | 29.13531024 | 34.80907664 | -0.483330481 |
| homeostatic | 9dpa | 61.11365615 | 42.78664865 | 51.9501524 | -0.514732862 |
| homeostatic | 9dpa | 197.074841 | 101.0889613 | 149.0819012 | -0.961817622 |
| homeostatic | 9dpa | 69.74290525 | 105.9542079 | 87.84855656 | 0.60049484 |
| homeostatic | 9dpa | 1934.091609 | 1584.619536 | 1759.355572 | -0.287904458 |
| homeostatic | 9dpa | 12580.38151 | 14741.64625 | 13661.01388 | 0.22882887 |
| homeostatic | 9dpa | 253.4034683 | 168.7667449 | 211.0851066 | -0.579919554 |
| homeostatic | 9dpa | 52.07888637 | 81.09089431 | 66.58489034 | 0.636257762 |
| homeostatic | 9dpa | 505.1683082 | 428.2567691 | 466.7125386 | -0.239867539 |
| homeostatic | 9dpa | 273.1469856 | 243.3267582 | 258.2368719 | -0.157083053 |
| homeostatic | 9dpa | 740.0590696 | 901.7359419 | 820.8975058 | 0.284461844 |
| homeostatic | 9dpa | 370.9007264 | 310.543371 | 340.7220487 | -0.260333998 |
| homeostatic | 9dpa | 91.77554293 | 43.83904634 | 67.80729464 | -1.066685581 |
| homeostatic | 9dpa | 20.31725442 | 62.29566338 | 41.3064589 | 1.611143936 |
| homeostatic | 9dpa | 97.46247036 | 118.8377259 | 108.1500981 | 0.273602458 |
| homeostatic | 9dpa | 1862.579097 | 1509.464114 | 1686.021605 | -0.304304784 |
| homeostatic | 9dpa | 218.9631095 | 255.1677089 | 237.0654092 | 0.225798443 |
| homeostatic | 9dpa | 45.42599289 | 19.43123459 | 32.42861374 | -1.215071342 |
| homeostatic | 9dpa | 95.86116812 | 67.14873465 | 81.50495138 | -0.510318946 |
| homeostatic | 9dpa | 1996.091232 | 2525.22666 | 2260.658946 | 0.338786093 |
| homeostatic | 9dpa | 113.6950027 | 30.5735405 | 72.13427158 | -1.891959851 |
| homeostatic | 9dpa | 4471.632469 | 3739.055884 | 4105.344176 | -0.258332723 |
| homeostatic | 9dpa | 162.5813349 | 197.9564416 | 180.2688883 | 0.283023758 |
| homeostatic | 9dpa | 363.0176247 | 319.556357 | 341.2869909 | -0.179962239 |
| homeostatic | 9dpa | 1449.319619 | 1807.763583 | 1628.541601 | 0.319316374 |
| homeostatic | 9dpa | 73.34132198 | 89.21482464 | 81.27807331 | 0.279232926 |
| homeostatic | 9dpa | 384.1758974 | 338.6133154 | 361.3946064 | -0.179192861 |

| | | | | | |
|---|---|---|---|---|---|
| homeostatic | 9dpa | 310.7212346 | 416.1132457 | 363.4172402 | 0.421580466 |
| homeostatic | 9dpa | 277.9597514 | 329.9194338 | 303.9395926 | 0.244672801 |
| homeostatic | 9dpa | 34.4542381 | 16.56746428 | 25.51085119 | -1.057435698 |
| homeostatic | 9dpa | 81.69674421 | 33.49808976 | 57.59741698 | -1.286988562 |
| homeostatic | 9dpa | 64.37531655 | 10.88019644 | 37.62775649 | -2.562759369 |
| homeostatic | 9dpa | 39.56127896 | 70.93131278 | 55.24629587 | 0.84180791 |
| homeostatic | 9dpa | 1717.499184 | 1905.770063 | 1811.634624 | 0.152076645 |
| homeostatic | 9dpa | 1655.187091 | 1901.461378 | 1778.324234 | 0.200786188 |
| homeostatic | 9dpa | 149.04832 | 182.1772291 | 165.6127745 | 0.283986684 |
| homeostatic | 9dpa | 1072.859812 | 909.312325 | 991.0860684 | -0.240074744 |
| homeostatic | 9dpa | 9.873587355 | 91.95785309 | 50.91572022 | 3.219674815 |
| homeostatic | 9dpa | 358.6107521 | 325.4172711 | 342.0140116 | -0.148583678 |
| homeostatic | 9dpa | 82.33866852 | 119.7434305 | 101.0410495 | 0.544011007 |
| homeostatic | 9dpa | 76.10295363 | 59.07703657 | 67.5899951 | -0.371729985 |
| homeostatic | 9dpa | 131.5828086 | 278.7937458 | 205.1882772 | 1.084957972 |
| homeostatic | 9dpa | 110.3230171 | 31.26606573 | 70.79454139 | -1.822964029 |
| homeostatic | 9dpa | 107.0462401 | 154.9414997 | 130.9938699 | 0.52793545 |
| homeostatic | 9dpa | 905.8988204 | 1012.566646 | 959.2327332 | 0.157770605 |
| homeostatic | 9dpa | 79.80252663 | 57.85890322 | 68.83071493 | -0.454187472 |
| homeostatic | 9dpa | 7.012966826 | 36.31616093 | 21.66456388 | 2.377930938 |
| homeostatic | 9dpa | 105.9558335 | 30.27931979 | 68.11757665 | -1.811456177 |
| homeostatic | 9dpa | 19.71652807 | 45.36890671 | 32.54271739 | 1.207663539 |
| homeostatic | 9dpa | 140.421426 | 116.2666594 | 128.3440427 | -0.276935568 |
| homeostatic | 9dpa | 3615.979108 | 5534.264278 | 4575.121693 | 0.614173251 |
| homeostatic | 9dpa | 1853.663275 | 1139.224379 | 1496.443827 | -0.701889368 |
| homeostatic | 9dpa | 144.4807382 | 121.9395077 | 133.2101229 | -0.255912019 |
| homeostatic | 9dpa | 147.6851067 | 179.3899014 | 163.537504 | 0.270434593 |
| homeostatic | 9dpa | 528.4886706 | 610.1223127 | 569.3054916 | 0.210201104 |
| homeostatic | 9dpa | 116.2343055 | 89.13736959 | 102.6858376 | -0.388551823 |
| homeostatic | 9dpa | 241.475729 | 391.8453815 | 316.6605552 | 0.69989902 |
| homeostatic | 9dpa | 49.84554622 | 12.98795588 | 31.41675105 | -1.934335744 |
| homeostatic | 9dpa | 71.54311344 | 147.0444643 | 109.2937888 | 1.037930934 |
| homeostatic | 9dpa | 32.83435382 | 22.43686595 | 27.63560988 | -0.555619298 |
| homeostatic | 9dpa | 2.480490924 | 42.6062216 | 22.54335626 | 4.087504842 |
| homeostatic | 9dpa | 735.8544456 | 958.4638842 | 847.1591649 | 0.382503154 |
| homeostatic | 9dpa | 36.76299885 | 10.71100378 | 23.73700131 | -1.780361562 |
| homeostatic | 9dpa | 89.73751244 | 66.96698293 | 78.35224768 | -0.435374338 |
| homeostatic | 9dpa | 246.8439904 | 183.2976578 | 215.0708241 | -0.425904782 |
| homeostatic | 9dpa | 141.5513701 | 239.6068558 | 190.5791129 | 0.757946505 |
| homeostatic | 9dpa | 793.9723344 | 692.4715922 | 743.2219633 | -0.198812261 |
| homeostatic | 9dpa | 720.5018225 | 649.3460595 | 684.923941 | -0.153454457 |
| homeostatic | 9dpa | 51.69729213 | 36.24798828 | 43.97264021 | -0.514600439 |
| homeostatic | 9dpa | 257.1838388 | 153.9097498 | 205.5467943 | -0.738164922 |
| homeostatic | 9dpa | 1601.337811 | 2162.474666 | 1881.906239 | 0.433302688 |
| homeostatic | 9dpa | 32.33588942 | 3.506298422 | 17.92109392 | -3.168141721 |

| | | | | | |
|---|---|---|---|---|---|
| homeostatic | 9dpa | 86.24942621 | 38.6171441 | 62.43328516 | -1.16025434 |
| homeostatic | 9dpa | 1347.678144 | 1038.602849 | 1193.140496 | -0.376503737 |
| homeostatic | 9dpa | 895.8401367 | 1087.122848 | 991.4814926 | 0.280051319 |
| homeostatic | 9dpa | 1359.462837 | 1222.218429 | 1290.840633 | -0.154906822 |
| homeostatic | 9dpa | 322.2884744 | 277.9846603 | 300.1365673 | -0.211835192 |
| homeostatic | 9dpa | 69.64679482 | 7.360461496 | 38.50362816 | -3.245697498 |
| homeostatic | 9dpa | 46.41785377 | 22.37621686 | 34.39703532 | -1.029784688 |
| homeostatic | 9dpa | 441.6479259 | 253.0147839 | 347.3313549 | -0.805704404 |
| homeostatic | 9dpa | 349.5317736 | 389.5460059 | 369.5388897 | 0.159437381 |
| homeostatic | 9dpa | 113.6356873 | 211.5394424 | 162.5875648 | 0.895861322 |
| homeostatic | 9dpa | 5519.859101 | 6314.319335 | 5917.089218 | 0.194249326 |
| homeostatic | 9dpa | 9973.547073 | 10887.59363 | 10430.57035 | 0.126539546 |
| homeostatic | 9dpa | 50.15904926 | 24.76928224 | 37.46416575 | -1.018177498 |
| homeostatic | 9dpa | 66.18628287 | 51.14913051 | 58.66770669 | -0.35901019 |
| homeostatic | 9dpa | 39.8104321 | 78.77405941 | 59.29224575 | 0.984500204 |
| homeostatic | 9dpa | 40.66030911 | 27.07817683 | 33.86924297 | -0.606802544 |
| homeostatic | 9dpa | 399.3899206 | 319.057444 | 359.2236823 | -0.328583154 |
| homeostatic | 9dpa | 35.17896966 | 20.26307225 | 27.72102096 | -0.802005339 |
| homeostatic | 9dpa | 60.84976175 | 41.41591064 | 51.13283619 | -0.571416567 |
| homeostatic | 9dpa | 44405.62096 | 51425.92762 | 47915.77429 | 0.211798643 |
| homeostatic | 9dpa | 219.6003923 | 163.6836254 | 191.6420088 | -0.425632901 |
| homeostatic | 9dpa | 17679.44701 | 21814.43105 | 19746.93903 | 0.303256358 |
| homeostatic | 9dpa | 171.8496993 | 121.3246424 | 146.5871708 | -0.507060326 |
| homeostatic | 9dpa | 5045.741072 | 4597.323717 | 4821.532394 | -0.134293893 |
| homeostatic | 9dpa | 31.95800526 | 15.44983 | 23.70391763 | -1.070502101 |
| homeostatic | 9dpa | 21.2231304 | 41.60946267 | 31.41629654 | 0.97700237 |
| homeostatic | 9dpa | 43.25544723 | 29.41861345 | 36.33703034 | -0.552441937 |
| homeostatic | 9dpa | 150.4671391 | 194.9643153 | 172.7157272 | 0.368911906 |
| homeostatic | 9dpa | 53.11792618 | 21.67152866 | 37.39472742 | -1.287912445 |
| homeostatic | 9dpa | 3108.506071 | 3497.711033 | 3303.108552 | 0.170167878 |
| homeostatic | 9dpa | 65.8229345 | 31.56919029 | 48.6960624 | -1.049610241 |
| homeostatic | 9dpa | 849.6872631 | 717.4755602 | 783.5814117 | -0.243278447 |
| homeostatic | 9dpa | 91.07788871 | 62.6298595 | 76.85387411 | -0.526937403 |
| homeostatic | 9dpa | 1804.835589 | 1189.434423 | 1497.135006 | -0.601983732 |
| homeostatic | 9dpa | 94.5552953 | 69.25144512 | 81.90337021 | -0.438156316 |
| homeostatic | 9dpa | 30.43382542 | 111.1827701 | 70.80829775 | 1.867661368 |
| homeostatic | 9dpa | 107.5905363 | 68.86820728 | 88.22937181 | -0.647243861 |
| homeostatic | 9dpa | 41.87998032 | 27.22764728 | 34.5538138 | -0.619406736 |
| homeostatic | 9dpa | 94.43987924 | 154.6822695 | 124.5610744 | 0.715048922 |
| homeostatic | 9dpa | 44.59805782 | 17.30752685 | 30.95279234 | -1.375847515 |
| homeostatic | 9dpa | 36.61342756 | 51.15895045 | 43.88618901 | 0.485059285 |
| homeostatic | 9dpa | 7.488026828 | 69.76597335 | 38.62700009 | 3.22353961 |
| homeostatic | 9dpa | 71.76944037 | 51.08588263 | 61.4276615 | -0.502889639 |
| homeostatic | 9dpa | 91.05576243 | 72.94890942 | 82.00233592 | -0.328093959 |
| homeostatic | 9dpa | 219.9333489 | 274.1173157 | 247.0253323 | 0.320200517 |

| | | | | | |
|---|---|---|---|---|---|
| homeostatic | 9dpa | 20.86705585 | 75.21252937 | 48.03979261 | 1.849368193 |
| homeostatic | 9dpa | 239.0999475 | 196.6122551 | 217.8561013 | -0.288212614 |
| homeostatic | 9dpa | 644.5485178 | 789.7986041 | 717.173561 | 0.292460836 |
| homeostatic | 9dpa | 1379.26064 | 488.4165078 | 933.838574 | -1.498104745 |
| homeostatic | 9dpa | 1307.854907 | 791.2533849 | 1049.554146 | -0.725875954 |
| homeostatic | 9dpa | 22151.5072 | 19319.58433 | 20735.54576 | -0.19723548 |
| homeostatic | 9dpa | 132.3964341 | 108.9726294 | 120.6845318 | -0.274210384 |
| homeostatic | 9dpa | 64.5644041 | 46.7839716 | 55.67418785 | -0.47146005 |
| homeostatic | 9dpa | 153.5967044 | 99.00049356 | 126.298599 | -0.62705448 |
| homeostatic | 9dpa | 560.493063 | 506.0977708 | 533.2954169 | -0.149502876 |
| homeostatic | 9dpa | 23147.97997 | 26469.38284 | 24808.6814 | 0.193535041 |
| homeostatic | 9dpa | 277.1861358 | 176.3217901 | 226.753963 | -0.653710905 |
| homeostatic | 9dpa | 277.1861358 | 176.3217901 | 226.753963 | -0.653710905 |
| homeostatic | 9dpa | 277.1861358 | 176.3217901 | 226.753963 | -0.653710905 |
| homeostatic | 9dpa | 519.3800753 | 369.515201 | 444.4476381 | -0.492848064 |
| homeostatic | 9dpa | 15.87325731 | 53.47532972 | 34.67429351 | 1.748850793 |
| homeostatic | 9dpa | 31.1569738 | 12.90739914 | 22.03218647 | -1.254780938 |
| homeostatic | 9dpa | 25.85455757 | 8.244223718 | 17.04939064 | -1.638947498 |
| homeostatic | 9dpa | 188.4628164 | 120.6031269 | 154.5329716 | -0.640173687 |
| homeostatic | 9dpa | 1926.115766 | 2203.47491 | 2064.795338 | 0.193463359 |
| homeostatic | 9dpa | 67.4127094 | 88.68202168 | 78.04736554 | 0.396435737 |
| homeostatic | 9dpa | 6505.378712 | 7505.683919 | 7005.531316 | 0.206507804 |
| homeostatic | 9dpa | 73.99504692 | 46.97476585 | 60.48490638 | -0.669744198 |
| homeostatic | 9dpa | 2967.232446 | 3299.968089 | 3133.600267 | 0.153443357 |
| homeostatic | 9dpa | 134.4621315 | 165.5057708 | 149.9839512 | 0.301349706 |
| homeostatic | 9dpa | 20.63572712 | 32.12497882 | 26.38035297 | 0.64529845 |
| homeostatic | 9dpa | 795.6527148 | 679.4647315 | 737.5587232 | -0.226034089 |
| homeostatic | 9dpa | 203.103749 | 142.1919626 | 172.6478558 | -0.513918961 |
| homeostatic | 9dpa | 189.0887972 | 150.3725755 | 169.7306863 | -0.326631635 |
| homeostatic | 9dpa | 569.9529495 | 660.3114711 | 615.1322103 | 0.215498883 |
| homeostatic | 9dpa | 83.11107347 | 12.14939091 | 47.63023219 | -2.771398515 |
| homeostatic | 9dpa | 83.11107347 | 12.14939091 | 47.63023219 | -2.771398515 |
| homeostatic | 9dpa | 35.99768412 | 63.68682706 | 49.84225559 | 0.8270384 |
| homeostatic | 9dpa | 498.9479084 | 418.3233164 | 458.6356124 | -0.257948555 |
| homeostatic | 9dpa | 401.5318924 | 502.9372426 | 452.2345675 | 0.325580682 |
| homeostatic | 9dpa | 307.8478228 | 353.6470905 | 330.7474566 | 0.203903486 |
| homeostatic | 9dpa | 36.57541231 | 22.3750111 | 29.47521171 | -0.684814886 |
| homeostatic | 9dpa | 47.55158736 | 79.94440239 | 63.74799488 | 0.746334417 |
| homeostatic | 9dpa | 240.2671887 | 190.957659 | 215.6124238 | -0.337193865 |
| homeostatic | 9dpa | 35.5449647 | 47.66766634 | 41.60631552 | 0.421495757 |
| homeostatic | 9dpa | 167.7828427 | 205.9828854 | 186.8828641 | 0.289743694 |
| homeostatic | 9dpa | 200.0255281 | 138.1934662 | 169.1094972 | -0.536151615 |
| homeostatic | 9dpa | 530.9456609 | 349.8797593 | 440.4127101 | -0.600389248 |
| homeostatic | 9dpa | 477.098505 | 422.09581 | 449.5971575 | -0.174581151 |
| homeostatic | 9dpa | 6.534794649 | 34.01399832 | 20.27439648 | 2.369726715 |

| | | | | | |
|---|---|---|---|---|---|
| homeostatic | 9dpa | 74.5273849 | 124.9567635 | 99.74207419 | 0.748592093 |
| homeostatic | 9dpa | 523.6540168 | 472.1721025 | 497.9130596 | -0.153357535 |
| homeostatic | 9dpa | 99.65926142 | 17.46873564 | 58.56399853 | -2.505971527 |
| homeostatic | 9dpa | 115.2000626 | 152.7645628 | 133.9823127 | 0.40362855 |
| homeostatic | 9dpa | 80.32333395 | 62.95565833 | 71.63949614 | -0.349454382 |
| homeostatic | 9dpa | 21.44879331 | 67.63821181 | 44.54350256 | 1.657332305 |
| homeostatic | 9dpa | 180.3861086 | 146.5381483 | 163.4621284 | -0.304914121 |
| homeostatic | 9dpa | 968.2754594 | 777.5423857 | 872.9089225 | -0.317006652 |
| homeostatic | 9dpa | 684.7878187 | 789.1217624 | 736.9547906 | 0.205369129 |
| homeostatic | 9dpa | 145.6539256 | 276.217542 | 210.9357338 | 0.92270516 |
| homeostatic | 9dpa | 78.55001046 | 52.7327286 | 65.64136953 | -0.575417298 |
| homeostatic | 9dpa | 1782.097801 | 1409.542775 | 1595.820288 | -0.339090884 |
| homeostatic | 9dpa | 276.8385083 | 214.1542875 | 245.4963979 | -0.375152403 |
| homeostatic | 9dpa | 42.12596677 | 20.72429421 | 31.42513049 | -1.037600409 |
| homeostatic | 9dpa | 17.04808924 | 31.48687542 | 24.26748233 | 0.882599562 |
| homeostatic | 9dpa | 8167.946994 | 9765.284146 | 8966.61557 | 0.257758948 |
| homeostatic | 9dpa | 289.9179645 | 367.3582782 | 328.6381213 | 0.339528823 |
| homeostatic | 9dpa | 1584.336123 | 1450.647688 | 1517.491906 | -0.126162429 |
| homeostatic | 9dpa | 48.24656713 | 29.96642378 | 39.10649546 | -0.6782888 |
| homeostatic | 9dpa | 296.4104109 | 179.7622722 | 238.0863415 | -0.720630435 |
| homeostatic | 9dpa | 1246.161115 | 296.7610548 | 771.4610851 | -2.070532747 |
| homeostatic | 9dpa | 46.65508076 | 107.1603907 | 76.90773574 | 1.199344998 |
| homeostatic | 9dpa | 89.70439768 | 61.26469071 | 75.48454419 | -0.552529698 |
| homeostatic | 9dpa | 58.55637726 | 215.4496393 | 137.0030083 | 1.87753785 |
| homeostatic | 9dpa | 287.0889448 | 131.102042 | 209.0954934 | -1.133350266 |
| homeostatic | 9dpa | 45.05289584 | 93.916957 | 69.48492642 | 1.063382402 |
| homeostatic | 9dpa | 24.2906208 | 52.7296268 | 38.5101238 | 1.118129396 |
| homeostatic | 9dpa | 42.63983184 | 137.8514082 | 90.24562 | 1.691358316 |
| homeostatic | 9dpa | 3017.460346 | 3549.484996 | 3283.472671 | 0.234806192 |
| homeostatic | 9dpa | 30.06781927 | 10.3421707 | 20.20499498 | -1.535946458 |
| homeostatic | 9dpa | 39.14158499 | 12.43091151 | 25.78624825 | -1.640024141 |
| homeostatic | 9dpa | 216.6267027 | 180.5793137 | 198.6030082 | -0.270884482 |
| homeostatic | 9dpa | 75.73714092 | 94.1477239 | 84.94243241 | 0.306891555 |
| homeostatic | 9dpa | 36.70523676 | 25.19708277 | 30.95115977 | -0.522996087 |
| homeostatic | 9dpa | 1454.317632 | 1202.459366 | 1328.388499 | -0.275823642 |
| homeostatic | 9dpa | 80.64777609 | 59.13535927 | 69.89156768 | -0.443178587 |
| homeostatic | 9dpa | 305.756986 | 258.7730878 | 282.2650369 | -0.234717311 |
| homeostatic | 9dpa | 72.46441024 | 25.18572252 | 48.82506638 | -1.52817485 |
| homeostatic | 9dpa | 127.5564629 | 97.98878894 | 112.7726259 | -0.383957822 |
| homeostatic | 9dpa | 380.407718 | 444.8440229 | 412.6258704 | 0.229325506 |
| homeostatic | 9dpa | 193.9568922 | 142.3194957 | 168.1381939 | -0.45345467 |
| homeostatic | 9dpa | 1380.106013 | 963.73347 | 1171.919742 | -0.517208982 |
| homeostatic | 9dpa | 382.9219491 | 541.2549772 | 462.0884632 | 0.501068574 |
| homeostatic | 9dpa | 197.4491981 | 150.0338756 | 173.7415369 | -0.389347756 |
| homeostatic | 9dpa | 130.0648686 | 106.493191 | 118.2790298 | -0.29559722 |

| | | | | | |
|---|---|---|---|---|---|
| homeostatic | 9dpa | 34.48175662 | 6.281974011 | 20.38186532 | -2.465288525 |
| homeostatic | 9dpa | 904.5299537 | 1127.812469 | 1016.171212 | 0.318576278 |
| homeostatic | 9dpa | 62.30028241 | 40.33923135 | 51.31975688 | -0.624254006 |
| homeostatic | 9dpa | 330.8588605 | 217.1797593 | 274.0193099 | -0.60526518 |
| homeostatic | 9dpa | 224.6814264 | 188.6214952 | 206.6514608 | -0.25185771 |
| homeostatic | 9dpa | 104.5454705 | 82.05349911 | 93.29948482 | -0.347304449 |
| homeostatic | 9dpa | 75.68611774 | 50.2217344 | 62.95392607 | -0.579980483 |
| homeostatic | 9dpa | 16.89014659 | 42.37773689 | 29.63394174 | 1.325295993 |
| homeostatic | 9dpa | 37.92245941 | 23.6464796 | 30.7844695 | -0.675428914 |
| homeostatic | 9dpa | 309.9849179 | 377.6835279 | 343.8342229 | 0.286156212 |
| homeostatic | 9dpa | 57.80635838 | 42.63817573 | 50.22226706 | -0.434408653 |
| homeostatic | 9dpa | 200.2323235 | 102.1190434 | 151.1756835 | -0.967186787 |
| homeostatic | 9dpa | 37582.07513 | 41287.42932 | 39434.75223 | 0.135686356 |
| homeostatic | 9dpa | 15.05055412 | 30.21514863 | 22.63285137 | 1.010641854 |
| homeostatic | 9dpa | 1089.271611 | 997.0365588 | 1043.154085 | -0.131404053 |
| homeostatic | 9dpa | 6.740787077 | 38.10408035 | 22.42243371 | 2.494037827 |
| homeostatic | 9dpa | 731.7320105 | 525.0834664 | 628.4077385 | -0.480779501 |
| homeostatic | 9dpa | 1415.760795 | 1282.572267 | 1349.166531 | -0.143470486 |
| homeostatic | 9dpa | 95.08448566 | 26.70006346 | 60.89227456 | -1.829912419 |
| homeostatic | 9dpa | 887.791472 | 555.7358433 | 721.7636577 | -0.675162912 |
| homeostatic | 9dpa | 556.444376 | 403.7657084 | 480.1050422 | -0.460939484 |
| homeostatic | 9dpa | 15.27074223 | 87.35877063 | 51.31475643 | 2.513025913 |
| homeostatic | 9dpa | 148.2117718 | 101.5295994 | 124.8706856 | -0.543424827 |
| homeostatic | 9dpa | 84.73530862 | 154.8433687 | 119.7893387 | 0.871864496 |
| homeostatic | 9dpa | 77.94757504 | 63.54432451 | 70.74594978 | -0.296957799 |
| homeostatic | 9dpa | 209.2022386 | 291.7037253 | 250.4529819 | 0.480888231 |
| homeostatic | 9dpa | 57.90945857 | 22.57461729 | 40.24203793 | -1.372076179 |
| homeostatic | 9dpa | 81.35373952 | 52.07004106 | 66.71189029 | -0.652423015 |
| homeostatic | 9dpa | 313.2778484 | 162.8199048 | 238.0488766 | -0.944650238 |
| homeostatic | 9dpa | 244.0308313 | 213.9271103 | 228.9789708 | -0.188309625 |
| homeostatic | 9dpa | 56.75218093 | 624.4491135 | 340.6006472 | 3.459607706 |
| homeostatic | 9dpa | 35.37530995 | 22.91706252 | 29.14618624 | -0.632764058 |
| homeostatic | 9dpa | 70.21558581 | 151.2381274 | 110.7268566 | 1.109066293 |
| homeostatic | 9dpa | 76.39920027 | 52.82850052 | 64.6138504 | -0.537293852 |
| homeostatic | 9dpa | 97.50340828 | 116.4225733 | 106.9629908 | 0.249433338 |
| homeostatic | 9dpa | 938.0442353 | 770.3196308 | 854.1819331 | -0.285672062 |
| homeostatic | 9dpa | 1131.239372 | 992.625742 | 1061.932557 | -0.187748031 |
| homeostatic | 9dpa | 85.49008128 | 15.67534916 | 50.58271522 | -2.436814727 |
| homeostatic | 9dpa | 196.0176151 | 244.0792882 | 220.0484516 | 0.316657498 |
| homeostatic | 9dpa | 251.2505083 | 74.81480499 | 163.0326566 | -1.746165128 |
| homeostatic | 9dpa | 598.7095526 | 459.3059641 | 529.0077583 | -0.380329333 |
| homeostatic | 9dpa | 4452.394673 | 5152.819416 | 4802.607044 | 0.210521335 |
| homeostatic | 9dpa | 258.9049469 | 331.080194 | 294.9925705 | 0.358595806 |
| homeostatic | 9dpa | 2041.09018 | 2565.011603 | 2303.050891 | 0.329685433 |
| homeostatic | 9dpa | 44.20995994 | 62.07041621 | 53.14018808 | 0.493240538 |

| | | | | | |
|---|---|---|---|---|---|
| homeostatic | 9dpa | 359.3031279 | 162.3309831 | 260.8170555 | -1.146023101 |
| homeostatic | 9dpa | 253.5192174 | 7.028758785 | 130.2739881 | -5.178812441 |
| homeostatic | 9dpa | 41.96414718 | 4.961070427 | 23.4626088 | -3.078860382 |
| homeostatic | 9dpa | 43.76722069 | 26.2428045 | 35.0050126 | -0.731337887 |
| homeostatic | 9dpa | 79.87823627 | 31.70330128 | 55.79076878 | -1.318589221 |
| homeostatic | 9dpa | 196.2176778 | 174.5403211 | 185.3789994 | -0.1737431 |
| homeostatic | 9dpa | 53.7963234 | 38.31122704 | 46.05377522 | -0.476872657 |
| homeostatic | 9dpa | 2138.561928 | 3763.198631 | 2950.88028 | 0.815364726 |
| homeostatic | 9dpa | 3388.788931 | 3079.940454 | 3234.364692 | -0.138659103 |
| homeostatic | 9dpa | 751.512355 | 608.0554945 | 679.7839248 | -0.304117468 |
| homeostatic | 9dpa | 37.77051061 | 70.47297439 | 54.1217425 | 0.896000201 |
| homeostatic | 9dpa | 12599.27164 | 14491.44388 | 13545.35776 | 0.202072705 |
| homeostatic | 9dpa | 16.63481443 | 30.34019646 | 23.48750545 | 0.863963414 |
| homeostatic | 9dpa | 122.7477438 | 178.8571826 | 150.8024632 | 0.542129482 |
| homeostatic | 9dpa | 475.2219029 | 266.9250371 | 371.07347 | -0.830903519 |
| homeostatic | 9dpa | 136.3849567 | 110.8143022 | 123.5996295 | -0.299031763 |
| homeostatic | 9dpa | 469.9634369 | 551.0547096 | 510.5090733 | 0.23231366 |
| homeostatic | 9dpa | 39.66518982 | 58.3189825 | 48.99208616 | 0.568659699 |
| homeostatic | 9dpa | 33.13046258 | 22.35085514 | 27.74065886 | -0.573763394 |
| homeostatic | 9dpa | 34.73943761 | 64.91966758 | 49.82955259 | 0.901896798 |
| homeostatic | 9dpa | 45.3769357 | 25.47910044 | 35.42801807 | -0.831683436 |
| homeostatic | 9dpa | 3.882680577 | 60.90640397 | 32.39454227 | 3.976630339 |
| homeostatic | 9dpa | 86.25841056 | 68.37029799 | 77.31435428 | -0.330630477 |
| homeostatic | 9dpa | 43976.63796 | 52950.44452 | 48463.54124 | 0.267905992 |
| homeostatic | 9dpa | 71.32127867 | 91.565678 | 81.44347834 | 0.364793977 |
| homeostatic | 9dpa | 142.3051202 | 73.54198348 | 107.9235519 | -0.957275115 |
| homeostatic | 9dpa | 122.1481272 | 271.2353028 | 196.691715 | 1.149471863 |
| homeostatic | 9dpa | 439.0561281 | 483.9573632 | 461.5067457 | 0.142512974 |
| homeostatic | 9dpa | 85.14205683 | 67.06303845 | 76.10254764 | -0.363483454 |
| homeostatic | 9dpa | 85.14205683 | 67.06303845 | 76.10254764 | -0.363483454 |
| homeostatic | 9dpa | 85.14205683 | 67.06303845 | 76.10254764 | -0.363483454 |
| homeostatic | 9dpa | 85.14205683 | 67.06303845 | 76.10254764 | -0.363483454 |
| homeostatic | 9dpa | 46.19190681 | 32.73767466 | 39.46479074 | -0.501695605 |
| homeostatic | 9dpa | 263.4024909 | 409.6589377 | 336.5307143 | 0.636179283 |
| homeostatic | 9dpa | 24.5673412 | 11.20417729 | 17.88575925 | -1.136966681 |
| homeostatic | 9dpa | 2644.214117 | 3027.608064 | 2835.911091 | 0.19544998 |
| homeostatic | 9dpa | 90.82259223 | 134.2534433 | 112.5380178 | 0.568462001 |
| homeostatic | 9dpa | 186.3863249 | 420.3643024 | 303.3753137 | 1.172999408 |
| homeostatic | 9dpa | 41.27253697 | 30.83101758 | 36.05177728 | -0.436424218 |
| homeostatic | 9dpa | 42.86847364 | 25.22515944 | 34.04681654 | -0.757320231 |
| homeostatic | 9dpa | 147.5133274 | 112.2833882 | 129.8983578 | -0.402328655 |
| homeostatic | 9dpa | 90.91295541 | 120.1045355 | 105.5087455 | 0.412346707 |
| homeostatic | 9dpa | 49.21939972 | 37.5842229 | 43.40181131 | -0.394167001 |
| homeostatic | 9dpa | 288.4554906 | 194.9319689 | 241.6937298 | -0.569783215 |
| homeostatic | 9dpa | 1842.121549 | 2351.363663 | 2096.742606 | 0.35173786 |

| | | | | | |
|---|---|---|---|---|---|
| homeostatic | 9dpa | 946.0122702 | 1014.127131 | 980.0697005 | 0.09999919 |
| homeostatic | 9dpa | 4759.219212 | 1920.297805 | 3339.758509 | -1.309334168 |
| homeostatic | 9dpa | 291.4028053 | 333.6945052 | 312.5486553 | 0.197147488 |
| homeostatic | 9dpa | 37.82167215 | 66.2612137 | 52.04144293 | 0.806185446 |
| homeostatic | 9dpa | 421.6375863 | 496.1605256 | 458.8990559 | 0.238612898 |
| homeostatic | 9dpa | 128.900498 | 101.4792421 | 115.1898701 | -0.334798133 |
| homeostatic | 9dpa | 6.656023847 | 61.79755322 | 34.22678853 | 3.218271142 |
| homeostatic | 9dpa | 695.8834843 | 189.5032792 | 442.6933817 | -1.877239125 |
| homeostatic | 9dpa | 1500.419862 | 1664.611006 | 1582.515434 | 0.150189182 |
| homeostatic | 9dpa | 320.2588196 | 133.7270475 | 226.9929336 | -1.257037969 |
| homeostatic | 9dpa | 87.75085354 | 114.7931837 | 101.2720186 | 0.390440795 |
| homeostatic | 9dpa | 73.47075688 | 58.25702016 | 65.86388852 | -0.335383875 |
| homeostatic | 9dpa | 5313.427795 | 5704.704632 | 5509.066213 | 0.102408408 |
| homeostatic | 9dpa | 9.502001382 | 51.62986163 | 30.56593151 | 2.439193435 |
| homeostatic | 9dpa | 52.61562559 | 71.86760343 | 62.24161451 | 0.448571711 |
| homeostatic | 9dpa | 21.04660677 | 33.70668058 | 27.37664367 | 0.671858726 |
| homeostatic | 9dpa | 224.5719977 | 423.4927929 | 324.0323953 | 0.914209165 |
| homeostatic | 9dpa | 716.2404857 | 852.0678749 | 784.1541803 | 0.251118692 |
| homeostatic | 9dpa | 571.9885912 | 653.2450104 | 612.6168008 | 0.19127666 |
| homeostatic | 9dpa | 122.7814511 | 291.1132364 | 206.9473438 | 1.24600535 |
| homeostatic | 9dpa | 59.35841198 | 44.75779431 | 52.05810315 | -0.404210603 |
| homeostatic | 9dpa | 157.4390956 | 113.7910646 | 135.6150801 | -0.475948588 |
| homeostatic | 9dpa | 2015.947774 | 2237.525543 | 2126.736659 | 0.150460522 |
| homeostatic | 9dpa | 68.7688692 | 43.89074104 | 56.32980512 | -0.654149734 |
| homeostatic | 9dpa | 971.8024444 | 1158.436828 | 1065.119636 | 0.255347535 |
| homeostatic | 9dpa | 318.9125786 | 409.6904318 | 364.3015052 | 0.36349728 |
| homeostatic | 9dpa | 49.23653185 | 28.20277113 | 38.71965149 | -0.80513715 |
| homeostatic | 9dpa | 219.5281283 | 251.343552 | 235.4358402 | 0.192422036 |
| homeostatic | 9dpa | 68.06426306 | 22.89078798 | 45.47752552 | -1.569046079 |
| homeostatic | 9dpa | 99.30189009 | 50.46840676 | 74.88514842 | -0.98386463 |
| homeostatic | 9dpa | 698.349689 | 628.6145203 | 663.4821046 | -0.150965773 |
| homeostatic | 9dpa | 32.68864474 | 61.8439254 | 47.26628507 | 0.915202065 |
| homeostatic | 9dpa | 11.4153099 | 35.5825562 | 23.49893305 | 1.648325844 |
| homeostatic | 9dpa | 60.18661968 | 38.63578686 | 49.41120327 | -0.649063864 |
| homeostatic | 9dpa | 416.1130058 | 564.8460203 | 490.479513 | 0.441509413 |
| homeostatic | 9dpa | 68.00786294 | 94.45202296 | 81.22994295 | 0.479656834 |
| homeostatic | 9dpa | 82.99494559 | 103.2874091 | 93.14117735 | 0.319696694 |
| homeostatic | 9dpa | 74.19281746 | 116.4172584 | 95.30503793 | 0.645178195 |
| homeostatic | 9dpa | 28.91689338 | 14.91550485 | 21.91619912 | -0.950908764 |
| homeostatic | 9dpa | 29.79614794 | 14.70794693 | 22.25204744 | -1.034567637 |
| homeostatic | 9dpa | 128.2617268 | 104.992844 | 116.6272854 | -0.287344101 |
| homeostatic | 9dpa | 68.71378046 | 100.590583 | 84.65218174 | 0.555825702 |
| homeostatic | 9dpa | 151.6386393 | 131.7915316 | 141.7150854 | -0.211586906 |
| homeostatic | 9dpa | 81.02274258 | 30.37071395 | 55.69672827 | -1.413396726 |
| homeostatic | 9dpa | 270.8827309 | 217.5300916 | 244.2064113 | -0.319479337 |

| | | | | | |
|---|---|---|---|---|---|
| homeostatic | 9dpa | 83.66915692 | 42.74037478 | 63.20476585 | -0.962198276 |
| homeostatic | 9dpa | 94.21386851 | 181.8631526 | 138.0385105 | 0.9498557 |
| homeostatic | 9dpa | 48.83407938 | 29.92990507 | 39.38199223 | -0.688982585 |
| homeostatic | 9dpa | 5277.689236 | 5971.594578 | 5624.641907 | 0.178644924 |
| homeostatic | 9dpa | 14.07782944 | 31.63059602 | 22.85421273 | 1.168015815 |
| homeostatic | 9dpa | 133.9678994 | 24.32684762 | 79.14737352 | -2.461537444 |
| homeostatic | 9dpa | 42.19087002 | 21.58419665 | 31.88753333 | -0.96974671 |
| homeostatic | 9dpa | 41.39387602 | 56.19236389 | 48.79311995 | 0.43710509 |
| homeostatic | 9dpa | 30.49362403 | 20.04644409 | 25.27003406 | -0.612373046 |
| homeostatic | 9dpa | 135.3103739 | 105.5714634 | 120.4409186 | -0.361144183 |
| homeostatic | 9dpa | 51.56103185 | 28.37610743 | 39.96856964 | -0.85370927 |
| homeostatic | 9dpa | 34.13202005 | 11.41125427 | 22.77163716 | -1.573548351 |
| homeostatic | 9dpa | 44.22815854 | 12.73867695 | 28.48341774 | -1.781776944 |
| homeostatic | 9dpa | 243.4203559 | 209.0672158 | 226.2437858 | -0.216444009 |
| homeostatic | 9dpa | 1020.364139 | 1331.943168 | 1176.153653 | 0.384891838 |
| homeostatic | 9dpa | 114.6820648 | 183.5205771 | 149.101321 | 0.6784919 |
| homeostatic | 9dpa | 624.3818808 | 462.0823188 | 543.2320998 | -0.433378144 |
| homeostatic | 9dpa | 43.44333932 | 68.38643969 | 55.9148895 | 0.665279363 |
| homeostatic | 9dpa | 36.70280633 | 25.58894797 | 31.14587715 | -0.531269447 |
| homeostatic | 9dpa | 206.6523867 | 251.9768758 | 229.3146312 | 0.287069391 |
| homeostatic | 9dpa | 63.23328648 | 26.02980693 | 44.6315467 | -1.284406066 |
| homeostatic | 9dpa | 1574.534258 | 1823.987837 | 1699.261048 | 0.213377706 |
| homeostatic | 9dpa | 45.94359978 | 7.70638879 | 26.82499429 | -2.573313806 |
| homeostatic | 9dpa | 112.0611393 | 57.39238588 | 84.7267626 | -0.966162652 |
| homeostatic | 9dpa | 112.0300489 | 6.678663661 | 59.35435626 | -4.056571336 |
| homeostatic | 9dpa | 168.1755009 | 93.48067755 | 130.8280892 | -0.844894757 |
| homeostatic | 9dpa | 300.3359295 | 327.2268105 | 313.78137 | 0.124580567 |
| homeostatic | 9dpa | 46.98844159 | 19.53134974 | 33.25989567 | -1.259092095 |
| homeostatic | 9dpa | 407.0334772 | 466.5237456 | 436.7786114 | 0.199623211 |
| homeostatic | 9dpa | 134.9709936 | 85.07640013 | 110.0236969 | -0.668075708 |
| homeostatic | 9dpa | 1147.713127 | 1367.456287 | 1257.584707 | 0.254000422 |
| homeostatic | 9dpa | 129.0443923 | 34.37534673 | 81.70986952 | -1.908811836 |
| homeostatic | 9dpa | 439.2339207 | 527.403839 | 483.3188798 | 0.263982163 |
| homeostatic | 9dpa | 30.38722958 | 77.10886932 | 53.74804945 | 1.346670902 |
| homeostatic | 9dpa | 840.1626665 | 710.0468095 | 775.104738 | -0.245342346 |
| homeostatic | 9dpa | 201.3276678 | 113.4081557 | 157.3679117 | -0.828082387 |
| homeostatic | 9dpa | 15.56199713 | 26.69691523 | 21.12945618 | 0.777393741 |
| homeostatic | 9dpa | 131.2577869 | 38.19547703 | 84.72663197 | -1.776086377 |
| homeostatic | 9dpa | 942.6035884 | 1121.756237 | 1032.179913 | 0.252157549 |
| homeostatic | 9dpa | 136.8776489 | 70.35246031 | 103.6150546 | -0.96108971 |
| homeostatic | 9dpa | 155.9393978 | 126.6294437 | 141.2844207 | -0.299219452 |
| homeostatic | 9dpa | 334.860049 | 371.6162548 | 353.2381519 | 0.155080916 |
| homeostatic | 9dpa | 199.9688554 | 90.27693818 | 145.1228968 | -1.142968316 |
| homeostatic | 9dpa | 603.5574601 | 691.7866634 | 647.6720617 | 0.196303427 |
| homeostatic | 9dpa | 19.66416394 | 48.42100274 | 34.04258334 | 1.293253325 |

| | | | | | |
|---|---|---|---|---|---|
| homeostatic | 9dpa | 134.1940666 | 115.6638973 | 124.9289819 | -0.222464121 |
| homeostatic | 9dpa | 83.44899265 | 100.370655 | 91.90982384 | 0.272542064 |
| homeostatic | 9dpa | 95.3276766 | 37.62500591 | 66.47634126 | -1.339573232 |
| homeostatic | 9dpa | 71.02141809 | 298.5355533 | 184.7784857 | 2.070577752 |
| homeostatic | 9dpa | 41.19655133 | 19.76516778 | 30.48085955 | -1.043313827 |
| homeostatic | 9dpa | 466.6103651 | 338.303257 | 402.4568111 | -0.465809882 |
| homeostatic | 9dpa | 232.7143892 | 379.80414 | 306.2592646 | 0.70600859 |
| homeostatic | 9dpa | 58.53178312 | 92.09886487 | 75.315324 | 0.650259534 |
| homeostatic | 9dpa | 58.53178312 | 92.09886487 | 75.315324 | 0.650259534 |
| homeostatic | 9dpa | 31.39345139 | 45.68868067 | 38.54106603 | 0.539033038 |
| homeostatic | 9dpa | 1184.910455 | 1351.849786 | 1268.380121 | 0.190912263 |
| homeostatic | 9dpa | 253.70147 | 465.3318041 | 359.516637 | 0.875559472 |
| homeostatic | 9dpa | 7.959824291 | 39.64239433 | 23.80110931 | 2.310618251 |
| homeostatic | 9dpa | 19.80810243 | 43.31969519 | 31.56389881 | 1.125959302 |
| homeostatic | 9dpa | 215.0611434 | 306.7605132 | 260.9108283 | 0.512277042 |
| homeostatic | 9dpa | 362.4388953 | 325.0014249 | 343.7201601 | -0.157230868 |
| homeostatic | 9dpa | 337.0337183 | 202.0095669 | 269.5216426 | -0.738377519 |
| homeostatic | 9dpa | 455.8435074 | 381.3808945 | 418.612201 | -0.254986581 |
| homeostatic | 9dpa | 50.90213284 | 35.40311062 | 43.15262173 | -0.522413378 |
| homeostatic | 9dpa | 27.71459391 | 48.92984818 | 38.32222105 | 0.815675955 |
| homeostatic | 9dpa | 44.78196689 | 22.48882942 | 33.63539816 | -1.000494194 |
| homeostatic | 9dpa | 10.1314502 | 37.92652938 | 24.02898979 | 1.902913906 |
| homeostatic | 9dpa | 37.31859085 | 77.42750202 | 57.37304644 | 1.054465761 |
| homeostatic | 9dpa | 33.68696682 | 18.79736509 | 26.24216595 | -0.837329575 |
| homeostatic | 9dpa | 275.6065888 | 240.6043687 | 258.1054787 | -0.194362593 |
| homeostatic | 9dpa | 403.2514484 | 545.4061844 | 474.3288164 | 0.434328877 |
| homeostatic | 9dpa | 77.64257271 | 58.59266241 | 68.11761756 | -0.422589432 |
| homeostatic | 9dpa | 98.57066389 | 68.53523627 | 83.55295008 | -0.518983407 |
| homeostatic | 9dpa | 1082.198261 | 1317.145272 | 1199.671767 | 0.284124264 |
| homeostatic | 9dpa | 762.7458759 | 617.3611566 | 690.0535162 | -0.303291563 |
| homeostatic | 9dpa | 66.87265884 | 22.15753251 | 44.51509567 | -1.581614811 |
| homeostatic | 9dpa | 13.54894593 | 72.725775 | 43.13736046 | 2.426044454 |
| homeostatic | 9dpa | 129.6799845 | 91.88722639 | 110.7836054 | -0.498642673 |
| homeostatic | 9dpa | 289.4090082 | 258.7098291 | 274.0594186 | -0.158069537 |
| homeostatic | 9dpa | 803.5638332 | 1013.437516 | 908.5006747 | 0.333597144 |
| homeostatic | 9dpa | 225.0475637 | 252.5833399 | 238.8154518 | 0.164091439 |
| homeostatic | 9dpa | 631.4433463 | 697.67463 | 664.5589881 | 0.148382862 |
| homeostatic | 9dpa | 1100.463407 | 914.5871158 | 1007.525261 | -0.265438111 |
| homeostatic | 9dpa | 128.2811211 | 78.12953283 | 103.2053269 | -0.71662355 |
| homeostatic | 9dpa | 556.4468434 | 730.2617662 | 643.3543048 | 0.391204535 |
| homeostatic | 9dpa | 22.57770865 | 83.55743749 | 53.06757307 | 1.88652946 |
| homeostatic | 9dpa | 9.353924863 | 76.07467036 | 42.71429761 | 3.023546712 |
| homeostatic | 9dpa | 531.0824829 | 271.4970313 | 401.2897571 | -0.967036662 |
| homeostatic | 9dpa | 133.7992274 | 94.12528021 | 113.9622538 | -0.503560208 |
| homeostatic | 9dpa | 17.21407459 | 89.38055081 | 53.2973127 | 2.379808863 |

| | | | | | |
|---|---|---|---|---|---|
| homeostatic | 9dpa | 42.4707212 | 60.5696933 | 51.52020725 | 0.520432046 |
| homeostatic | 9dpa | 4372.174573 | 5201.310158 | 4786.742366 | 0.250391244 |
| homeostatic | 9dpa | 25.88218159 | 38.40053036 | 32.14135597 | 0.558047894 |
| homeostatic | 9dpa | 75.98412708 | 93.8014564 | 84.89279174 | 0.297589463 |
| homeostatic | 9dpa | 127.9058519 | 88.50693585 | 108.2063939 | -0.533971434 |
| homeostatic | 9dpa | 57.27649423 | 32.50018162 | 44.88833792 | -0.815803105 |
| homeostatic | 9dpa | 9292.399808 | 10239.14538 | 9765.772595 | 0.140233658 |
| homeostatic | 9dpa | 13.89824043 | 72.17254471 | 43.03539257 | 2.374176665 |
| homeostatic | 9dpa | 1449.093679 | 859.8969082 | 1154.495293 | -0.752743671 |
| homeostatic | 9dpa | 39.87592866 | 28.15670873 | 34.0163187 | -0.507717449 |
| homeostatic | 9dpa | 85.08899477 | 52.66435142 | 68.8766731 | -0.681980211 |
| homeostatic | 9dpa | 82.06615472 | 48.13387655 | 65.10001564 | -0.761503047 |
| homeostatic | 9dpa | 281.0667229 | 323.5356885 | 302.3012057 | 0.205068827 |
| homeostatic | 9dpa | 422.5541755 | 563.0021531 | 492.7781643 | 0.412299805 |
| homeostatic | 9dpa | 52.00689664 | 31.03610556 | 41.5215011 | -0.749948732 |
| homeostatic | 9dpa | 50.85883319 | 22.79819965 | 36.82851642 | -1.147874463 |
| homeostatic | 9dpa | 24.63964172 | 9.074915154 | 16.85727844 | -1.416099194 |
| homeostatic | 9dpa | 205.3909032 | 170.8316821 | 188.1112927 | -0.269357402 |
| homeostatic | 9dpa | 38.63140656 | 95.67348505 | 67.1524458 | 1.306990493 |
| homeostatic | 9dpa | 323.6816827 | 402.4129293 | 363.047306 | 0.309685168 |
| homeostatic | 9dpa | 1391.603653 | 1268.834568 | 1330.219111 | -0.133018963 |
| homeostatic | 9dpa | 17.56474747 | 100.40445 | 58.98459873 | 2.510825954 |
| homeostatic | 9dpa | 81.62551835 | 57.08234248 | 69.35393042 | -0.514040986 |
| homeostatic | 9dpa | 2114.579286 | 1590.540814 | 1852.56005 | -0.411339868 |
| homeostatic | 9dpa | 7.215973596 | 114.2424824 | 60.72922801 | 3.979604868 |
| homeostatic | 9dpa | 360.0500515 | 289.928531 | 324.9892913 | -0.310076074 |
| homeostatic | 9dpa | 112.3276158 | 29.14888921 | 70.73825251 | -1.948227877 |
| homeostatic | 9dpa | 36.83451124 | 24.45723637 | 30.6458738 | -0.613318296 |
| homeostatic | 9dpa | 71.58117998 | 43.00300409 | 57.29209204 | -0.732863159 |
| homeostatic | 9dpa | 400.7622517 | 496.13053 | 448.4463909 | 0.308820478 |
| homeostatic | 9dpa | 41.6907357 | 31.11124217 | 36.40098894 | -0.412480562 |
| homeostatic | 9dpa | 103.3395428 | 147.8954747 | 125.6175087 | 0.51699878 |
| homeostatic | 9dpa | 43.14231147 | 32.01518619 | 37.57874883 | -0.420713519 |
| homeostatic | 9dpa | 149.6767048 | 193.6170248 | 171.6468648 | 0.368006926 |
| homeostatic | 9dpa | 3.637637447 | 66.13008389 | 34.88386067 | 4.183284205 |
| homeostatic | 9dpa | 493.9510426 | 794.6626792 | 644.3068609 | 0.685860247 |
| homeostatic | 9dpa | 258.7661212 | 211.2928171 | 235.0294692 | -0.29677638 |
| homeostatic | 9dpa | 267.642787 | 211.5172896 | 239.5800383 | -0.339797286 |
| homeostatic | 9dpa | 1134.615645 | 1348.086378 | 1241.351011 | 0.249787472 |
| homeostatic | 9dpa | 41.67028611 | 19.51557171 | 30.59292891 | -1.074954557 |
| homeostatic | 9dpa | 11.95223732 | 105.5887151 | 58.77047623 | 3.14281175 |
| homeostatic | 9dpa | 902.7846561 | 289.5058288 | 596.1452424 | -1.640844119 |
| homeostatic | 9dpa | 95.17341682 | 72.323228 | 83.74832241 | -0.404893829 |
| homeostatic | 9dpa | 137.0856551 | 96.14410215 | 116.6148786 | -0.516641548 |
| homeostatic | 9dpa | 122.8397169 | 155.5422622 | 139.1909896 | 0.341087098 |

| | | | | | |
|---|---|---|---|---|---|
| homeostatic | 9dpa | 435.0350017 | 480.2873183 | 457.66116 | 0.145914005 |
| homeostatic | 9dpa | 91.86704329 | 63.91895187 | 77.89299758 | -0.523617078 |
| homeostatic | 9dpa | 354.3919351 | 284.7581327 | 319.5750339 | -0.321052727 |
| homeostatic | 9dpa | 478.3109207 | 409.3049779 | 443.8079493 | -0.219055684 |
| homeostatic | 9dpa | 107.9750845 | 12.28455534 | 60.12981993 | -3.135063282 |
| homeostatic | 9dpa | 826.71674 | 916.0023679 | 871.3595539 | 0.149257097 |
| homeostatic | 9dpa | 80.1169638 | 43.13028169 | 61.62362275 | -0.906121908 |
| homeostatic | 9dpa | 326.8767155 | 282.8139671 | 304.8453413 | -0.202523569 |
| homeostatic | 9dpa | 1903.073165 | 1560.945714 | 1732.00944 | -0.284890644 |
| homeostatic | 9dpa | 242.409109 | 269.682295 | 256.045702 | 0.156526189 |
| homeostatic | 9dpa | 189.2124549 | 219.6380294 | 204.4252421 | 0.213267354 |
| homeostatic | 9dpa | 968.7119244 | 850.2068317 | 909.4593781 | -0.187935504 |
| homeostatic | 9dpa | 1282.961285 | 1548.461877 | 1415.711581 | 0.271569353 |
| homeostatic | 9dpa | 1733.356084 | 1468.011188 | 1600.683636 | -0.240153866 |
| homeostatic | 9dpa | 98.94394169 | 116.8291648 | 107.8865533 | 0.241352145 |
| homeostatic | 9dpa | 149.7471073 | 97.56437045 | 123.6557389 | -0.616646361 |
| homeostatic | 9dpa | 272.0384036 | 298.3880866 | 285.2132451 | 0.134293731 |
| homeostatic | 9dpa | 205.4837272 | 158.2217105 | 181.8527189 | -0.374062307 |
| homeostatic | 9dpa | 203.709815 | 234.7089386 | 219.2093768 | 0.213040938 |
| homeostatic | 9dpa | 74.73965336 | 39.62071407 | 57.18018372 | -0.912876235 |
| homeostatic | 9dpa | 482.3037259 | 381.8880934 | 432.0959097 | -0.338393893 |
| homeostatic | 9dpa | 68.46067409 | 35.47439725 | 51.96753567 | -0.955348402 |
| homeostatic | 9dpa | 338.1462185 | 291.6007044 | 314.8734615 | -0.21398493 |
| homeostatic | 9dpa | 23.46376998 | 37.47558736 | 30.46967867 | 0.668932235 |
| homeostatic | 9dpa | 108.5556633 | 56.01162963 | 82.28364646 | -0.950007089 |
| homeostatic | 9dpa | 160.7881718 | 194.8698047 | 177.8289883 | 0.283220272 |
| homeostatic | 9dpa | 718.9394123 | 825.083624 | 772.0115181 | 0.200927897 |
| homeostatic | 9dpa | 53.01658717 | 68.77563508 | 60.89611112 | 0.360339658 |
| homeostatic | 9dpa | 1819.065316 | 1976.515042 | 1897.790179 | 0.121781233 |
| homeostatic | 9dpa | 1973.774056 | 2398.624127 | 2186.199091 | 0.281888026 |
| homeostatic | 9dpa | 5.269352212 | 42.89069314 | 24.08002268 | 3.030500607 |
| homeostatic | 9dpa | 95.14468034 | 78.24754402 | 86.69611218 | -0.285426599 |
| homeostatic | 9dpa | 103.5203026 | 192.6135913 | 148.066947 | 0.896173308 |
| homeostatic | 9dpa | 2188.980496 | 1888.838121 | 2038.909308 | -0.212220523 |
| homeostatic | 9dpa | 80.67282304 | 46.85018848 | 63.76150576 | -0.79029155 |
| homeostatic | 9dpa | 50.44044254 | 74.4460327 | 62.44323762 | 0.563989341 |
| homeostatic | 9dpa | 179.0556429 | 79.765982 | 129.4108125 | -1.163606628 |
| homeostatic | 9dpa | 144.0794168 | 106.2127997 | 125.1461082 | -0.432444544 |
| homeostatic | 9dpa | 164.0430483 | 137.5239082 | 150.7834783 | -0.251614681 |
| homeostatic | 9dpa | 171.7163778 | 106.6633183 | 139.189848 | -0.690222533 |
| homeostatic | 9dpa | 115.8293528 | 147.1496744 | 131.4895136 | 0.348648706 |
| homeostatic | 9dpa | 478.7755975 | 533.0837608 | 505.9296791 | 0.157119316 |
| homeostatic | 9dpa | 232.591941 | 164.2636202 | 198.4277806 | -0.499126317 |
| homeostatic | 9dpa | 607.9151307 | 448.0848199 | 527.9999753 | -0.438977292 |
| homeostatic | 9dpa | 160.4276805 | 78.14236818 | 119.2850243 | -1.036372869 |

| | | | | | |
|---|---|---|---|---|---|
| homeostatic | 9dpa | 39.75500501 | 17.02326612 | 28.38913556 | -1.226699884 |
| homeostatic | 9dpa | 2556.600618 | 2208.893166 | 2382.746892 | -0.210923667 |
| homeostatic | 9dpa | 41.94081696 | 67.60948897 | 54.77515296 | 0.694633062 |
| homeostatic | 9dpa | 263.4519584 | 131.2754708 | 197.3637146 | -1.003490792 |
| homeostatic | 9dpa | 91.89007898 | 57.14131363 | 74.51569631 | -0.695571705 |
| homeostatic | 9dpa | 409.3416557 | 365.7828792 | 387.5622674 | -0.160243113 |
| homeostatic | 9dpa | 944.5824197 | 1196.153757 | 1070.368088 | 0.340287575 |
| homeostatic | 9dpa | 77.45972624 | 45.94377482 | 61.70175053 | -0.761459213 |
| homeostatic | 9dpa | 144.3065557 | 114.7078744 | 129.507215 | -0.329626286 |
| homeostatic | 9dpa | 74.83849366 | 59.76058646 | 67.29954006 | -0.333968725 |
| homeostatic | 9dpa | 247.4655883 | 344.9641001 | 296.2148442 | 0.476426741 |
| homeostatic | 9dpa | 281.566495 | 351.051306 | 316.3089005 | 0.314991237 |
| homeostatic | 9dpa | 659.5605282 | 584.3337236 | 621.9471259 | -0.171797251 |
| homeostatic | 9dpa | 219.4427262 | 173.7527935 | 196.5977598 | -0.336895687 |
| homeostatic | 9dpa | 28.9439245 | 44.53779529 | 36.7408599 | 0.614859893 |
| homeostatic | 9dpa | 52.28672204 | 40.9026163 | 46.59466917 | -0.360305029 |
| homeostatic | 9dpa | 3950.644292 | 3532.376831 | 3741.510562 | -0.16071603 |
| homeostatic | 9dpa | 27.89353662 | 45.0152069 | 36.45437176 | 0.67423678 |
| homeostatic | 9dpa | 96.30852138 | 62.45357232 | 79.38104685 | -0.621253899 |
| homeostatic | 9dpa | 69.57093982 | 89.32332962 | 79.44713472 | 0.346290633 |
| homeostatic | 9dpa | 4066.521993 | 4743.548395 | 4405.035194 | 0.222516785 |
| homeostatic | 9dpa | 564.9995225 | 638.7769376 | 601.8882301 | 0.174619649 |
| homeostatic | 9dpa | 453.8368049 | 404.5778485 | 429.2073267 | -0.166213333 |
| homeostatic | 9dpa | 60.40179262 | 36.81003973 | 48.60591618 | -0.712240158 |
| homeostatic | 9dpa | 296.8530858 | 243.8800613 | 270.3665735 | -0.290288998 |
| homeostatic | 9dpa | 466.9220073 | 398.1209181 | 432.5214627 | -0.231339068 |
| homeostatic | 9dpa | 86.60217711 | 57.57153575 | 72.08685643 | -0.596706698 |
| homeostatic | 9dpa | 8178.965676 | 9108.984329 | 8643.975002 | 0.155667365 |
| homeostatic | 9dpa | 426.8097283 | 303.7864855 | 365.2981069 | -0.492439852 |
| homeostatic | 9dpa | 392.0121671 | 292.0093964 | 342.0107817 | -0.429026922 |
| homeostatic | 9dpa | 120.3721631 | 80.5916347 | 100.4818989 | -0.577701885 |
| homeostatic | 9dpa | 319.3335868 | 192.0382388 | 255.6859128 | -0.735155391 |
| homeostatic | 9dpa | 197.3052467 | 403.3116499 | 300.3084483 | 1.030798824 |
| homeostatic | 9dpa | 140.170819 | 13.74164549 | 76.95623222 | -3.356395206 |
| homeostatic | 9dpa | 122.800362 | 173.3324399 | 148.066401 | 0.503868157 |
| homeostatic | 9dpa | 21.5809079 | 33.00857031 | 27.2947391 | 0.61233699 |
| homeostatic | 9dpa | 69.17408778 | 87.04614087 | 78.11011432 | 0.319925501 |
| homeostatic | 9dpa | 325.803777 | 293.4370584 | 309.6204177 | -0.160071558 |
| homeostatic | 9dpa | 539.5925524 | 606.4202854 | 573.0064189 | 0.17139778 |
| homeostatic | 9dpa | 45.90169019 | 60.66229394 | 53.28199206 | 0.388253277 |
| homeostatic | 9dpa | 155.6605586 | 206.423569 | 181.0420638 | 0.411175862 |
| homeostatic | 9dpa | 44.30520154 | 98.58155324 | 71.44337739 | 1.153676135 |
| homeostatic | 9dpa | 103.5173131 | 81.31792479 | 92.41761892 | -0.345613449 |
| homeostatic | 9dpa | 58.3508345 | 27.14393143 | 42.74738297 | -1.113811326 |
| homeostatic | 9dpa | 1321.038091 | 1481.906891 | 1401.472491 | 0.167696951 |

| | | | | | |
|---|---|---|---|---|---|
| homeostatic | 9dpa | 326.9761353 | 414.0280163 | 370.5020758 | 0.341587061 |
| homeostatic | 9dpa | 287.8745735 | 197.0650635 | 242.4698185 | -0.548000255 |
| homeostatic | 9dpa | 89.96626609 | 56.60327954 | 73.28477281 | -0.675872316 |
| homeostatic | 9dpa | 26.60924727 | 55.41604996 | 41.01264862 | 1.063931427 |
| homeostatic | 9dpa | 180.1320089 | 203.1200005 | 191.6260047 | 0.171855326 |
| homeostatic | 9dpa | 24.9794922 | 56.62256505 | 40.80102863 | 1.181109315 |
| homeostatic | 9dpa | 160.4397664 | 193.7623873 | 177.1010768 | 0.26948894 |
| homeostatic | 9dpa | 289.6626295 | 322.3356329 | 305.9991312 | 0.156906577 |
| homeostatic | 9dpa | 284.4138247 | 319.322044 | 301.8679344 | 0.170697011 |
| homeostatic | 9dpa | 207.026966 | 254.4931927 | 230.7600794 | 0.29984568 |
| homeostatic | 9dpa | 1437.857887 | 1628.012922 | 1532.935405 | 0.17851636 |
| homeostatic | 9dpa | 84.47849741 | 108.395655 | 96.43707622 | 0.369836448 |
| homeostatic | 9dpa | 151.0728834 | 81.76319345 | 116.4180384 | -0.889423055 |
| homeostatic | 9dpa | 241.4829303 | 188.908515 | 215.1957226 | -0.357300988 |
| homeostatic | 9dpa | 71.02563872 | 53.91825164 | 62.47194518 | -0.400620735 |
| homeostatic | 9dpa | 995.5785072 | 858.5308223 | 927.0546648 | -0.213426772 |
| homeostatic | 9dpa | 160.7287174 | 15.68161491 | 88.20516615 | -3.357817994 |
| homeostatic | 9dpa | 48.43666954 | 159.8675215 | 104.1520955 | 1.722584726 |
| homeostatic | 9dpa | 46.29637678 | 92.98523549 | 69.64080613 | 1.009831576 |
| homeostatic | 9dpa | 114.430513 | 7.179563436 | 60.80503824 | -3.983821723 |
| homeostatic | 9dpa | 109.2525319 | 170.0185372 | 139.6355345 | 0.635490977 |
| homeostatic | 9dpa | 616.4360652 | 503.2795471 | 559.8578061 | -0.289662932 |
| homeostatic | 9dpa | 18887.70195 | 23292.93864 | 21090.3203 | 0.302431941 |
| homeostatic | 9dpa | 113.7432506 | 68.75267668 | 91.24796366 | -0.732001837 |
| homeostatic | 9dpa | 94.40107714 | 10.6308652 | 52.51597117 | -3.150005913 |
| homeostatic | 9dpa | 110.183095 | 75.90401617 | 93.04355557 | -0.537778222 |
| homeostatic | 9dpa | 137.6983815 | 194.3771058 | 166.0377436 | 0.496916816 |
| homeostatic | 9dpa | 85.60543099 | 138.4631478 | 112.0342894 | 0.695831461 |
| homeostatic | 9dpa | 266.5904475 | 216.64044 | 241.6154438 | -0.294101567 |
| homeostatic | 9dpa | 198.569724 | 75.05812757 | 136.8139258 | -1.406247854 |
| homeostatic | 9dpa | 68.79257996 | 138.0121553 | 103.4023676 | 1.006174163 |
| homeostatic | 9dpa | 31.47939472 | 20.82219629 | 26.15079551 | -0.588686224 |
| homeostatic | 9dpa | 1320.337291 | 1173.170429 | 1246.75386 | -0.168476112 |
| homeostatic | 9dpa | 241.1105104 | 196.3246467 | 218.7175786 | -0.304898916 |
| homeostatic | 9dpa | 449.2369607 | 400.8435087 | 425.0402347 | -0.16274454 |
| homeostatic | 9dpa | 116.6088093 | 22.90821168 | 69.75851051 | -2.340452915 |
| homeostatic | 9dpa | 320.1929725 | 432.4945268 | 376.3437496 | 0.43559915 |
| homeostatic | 9dpa | 1229.632623 | 1398.517205 | 1314.074914 | 0.186697193 |
| homeostatic | 9dpa | 181.9656343 | 214.7186886 | 198.3421615 | 0.231467139 |
| homeostatic | 9dpa | 250.7553417 | 163.8475999 | 207.3014708 | -0.612226909 |
| homeostatic | 9dpa | 46370.8308 | 53054.9357 | 49712.88325 | 0.194270294 |
| homeostatic | 9dpa | 108.8207614 | 179.9799059 | 144.4003337 | 0.724238891 |
| homeostatic | 9dpa | 65.58056059 | 40.97830275 | 53.27943167 | -0.684783423 |
| homeostatic | 9dpa | 54.2981845 | 86.87405475 | 70.58611963 | 0.675575231 |
| homeostatic | 9dpa | 112.6576986 | 86.1118627 | 99.38478064 | -0.387635465 |

| | | | | | |
|---|---|---|---|---|---|
| homeostatic | 9dpa | 35.37538919 | 71.57409101 | 53.4747401 | 1.010770258 |
| homeostatic | 9dpa | 70.57226292 | 134.2021706 | 102.3872167 | 0.928803336 |
| homeostatic | 9dpa | 93.20328666 | 67.67115836 | 80.43722251 | -0.468037835 |
| homeostatic | 9dpa | 1890.465256 | 1698.606023 | 1794.53564 | -0.155975937 |
| homeostatic | 9dpa | 53.24940784 | 40.00072013 | 46.62506398 | -0.398291472 |
| homeostatic | 9dpa | 750.7217347 | 1022.567023 | 886.6443789 | 0.445309095 |
| homeostatic | 9dpa | 60.73236851 | 32.20795244 | 46.47016048 | -0.915403748 |
| homeostatic | 9dpa | 98.38253632 | 128.1641481 | 113.2733422 | 0.383231326 |
| homeostatic | 9dpa | 57.56985936 | 95.7870047 | 76.67843203 | 0.732112325 |
| homeostatic | 9dpa | 22.92707563 | 39.18650847 | 31.05679205 | 0.766921684 |
| homeostatic | 9dpa | 480.7857339 | 391.2818726 | 436.0338032 | -0.298239237 |
| homeostatic | 9dpa | 3019.568211 | 3535.450029 | 3277.50912 | 0.227645179 |
| homeostatic | 9dpa | 23.79467961 | 37.73486516 | 30.76477239 | 0.666727679 |
| homeostatic | 9dpa | 554.0117547 | 468.3976195 | 511.2046871 | -0.243777497 |
| homeostatic | 9dpa | 70.81926108 | 100.7873303 | 85.80329569 | 0.517265519 |
| homeostatic | 9dpa | 389.9462532 | 354.444592 | 372.1954226 | -0.129875583 |
| homeostatic | 9dpa | 43.43890522 | 30.90664561 | 37.17277542 | -0.481395931 |
| homeostatic | 9dpa | 7.441472771 | 63.84362292 | 35.64254785 | 3.093075634 |
| homeostatic | 9dpa | 56.01760047 | 111.4249108 | 83.72125562 | 0.98822563 |
| homeostatic | 9dpa | 134.7260929 | 75.92600886 | 105.3260509 | -0.828388135 |
| homeostatic | 9dpa | 61.43141714 | 40.65506807 | 51.04324261 | -0.58948032 |
| homeostatic | 9dpa | 41631.77157 | 49474.68501 | 45553.22829 | 0.24904418 |
| homeostatic | 9dpa | 9.630601764 | 30.68869002 | 20.15964589 | 1.66882163 |
| homeostatic | 9dpa | 61.2932959 | 76.12150989 | 68.70740289 | 0.311099288 |
| homeostatic | 9dpa | 67.84535107 | 26.3475121 | 47.09643159 | -1.366365799 |
| homeostatic | 9dpa | 1809.740467 | 1492.931743 | 1651.336105 | -0.277209993 |
| homeostatic | 9dpa | 1358.107229 | 1057.861014 | 1207.984122 | -0.359068626 |
| homeostatic | 9dpa | 283.9223406 | 321.2085366 | 302.5654386 | 0.175161869 |
| homeostatic | 9dpa | 90.74428272 | 108.6669028 | 99.70559274 | 0.254242283 |
| homeostatic | 9dpa | 484.7365998 | 371.1869225 | 427.9617611 | -0.389058059 |
| homeostatic | 9dpa | 107.0404626 | 150.4751439 | 128.7578033 | 0.497119355 |
| homeostatic | 9dpa | 281.449131 | 219.8455115 | 250.6473213 | -0.35552898 |
| homeostatic | 9dpa | 397.0326032 | 327.4244537 | 362.2285284 | -0.277012565 |
| homeostatic | 9dpa | 38.66187359 | 26.00228262 | 32.33207811 | -0.577468601 |
| homeostatic | 9dpa | 26.41955487 | 5.01790418 | 15.71872952 | -2.387577935 |
| homeostatic | 9dpa | 25.65126868 | 60.91573827 | 43.28350347 | 1.250433229 |
| homeostatic | 9dpa | 601.3383196 | 548.3570185 | 574.8476691 | -0.137859682 |
| homeostatic | 9dpa | 155.0413736 | 225.4301915 | 190.2357825 | 0.538349518 |
| homeostatic | 9dpa | 68.65947766 | 52.89095215 | 60.77521491 | -0.389599434 |
| homeostatic | 9dpa | 21.80029629 | 43.37522246 | 32.58775937 | 0.995293414 |
| homeostatic | 9dpa | 232.8889018 | 272.1864713 | 252.5376865 | 0.22259665 |
| homeostatic | 9dpa | 590.2736706 | 681.9033051 | 636.0884878 | 0.207430066 |
| homeostatic | 9dpa | 213.4202687 | 141.0918131 | 177.2560409 | -0.596658581 |
| homeostatic | 9dpa | 866.6189506 | 805.6543067 | 836.1366287 | -0.108876776 |
| homeostatic | 9dpa | 14.99828979 | 27.49053953 | 21.24441466 | 0.88335439 |

| | | | | | |
|---|---|---|---|---|---|
| homeostatic | 9dpa | 257.6748372 | 336.8202125 | 297.2475249 | 0.382457395 |
| homeostatic | 9dpa | 231.1343423 | 177.849039 | 204.4916906 | -0.383732378 |
| homeostatic | 9dpa | 33.3909841 | 47.90931744 | 40.65015077 | 0.527084289 |
| homeostatic | 9dpa | 2462.330685 | 2245.656067 | 2353.993376 | -0.132572663 |
| homeostatic | 9dpa | 8.117970295 | 62.43990664 | 35.27893847 | 2.935324024 |
| homeostatic | 9dpa | 91.12010222 | 6.010797295 | 48.56544976 | -3.90907379 |
| homeostatic | 9dpa | 196.2561045 | 266.1362448 | 231.1961746 | 0.443560785 |
| homeostatic | 9dpa | 340.4000325 | 386.4849119 | 363.4424722 | 0.180889683 |
| homeostatic | 9dpa | 135.2537591 | 87.27613823 | 111.2649487 | -0.639898477 |
| homeostatic | 9dpa | 256.4250192 | 417.6883321 | 337.0566756 | 0.703270315 |
| homeostatic | 9dpa | 38.48064752 | 24.50379624 | 31.49222188 | -0.657400872 |
| homeostatic | 9dpa | 438.60229 | 531.0448858 | 484.8235879 | 0.277485415 |
| homeostatic | 9dpa | 101.5168367 | 74.40358905 | 87.96021286 | -0.453622538 |
| homeostatic | 9dpa | 232.6745826 | 306.177527 | 269.4260548 | 0.400208696 |
| homeostatic | 9dpa | 53.91956272 | 146.8243555 | 100.3719591 | 1.44482291 |
| homeostatic | 9dpa | 77.17022285 | 139.9350193 | 108.5526211 | 0.856249308 |
| homeostatic | 9dpa | 224.1485335 | 303.8099097 | 263.9792216 | 0.442195127 |
| homeostatic | 9dpa | 63.81495434 | 26.67714437 | 45.24604936 | -1.266675866 |
| homeostatic | 9dpa | 154.5239481 | 93.90811481 | 124.2160314 | -0.711947534 |
| homeostatic | 9dpa | 146.4344939 | 118.997407 | 132.7159504 | -0.302785116 |
| homeostatic | 9dpa | 162.2174449 | 105.9672445 | 134.0923447 | -0.620133307 |
| homeostatic | 9dpa | 130.315458 | 223.8100844 | 177.0627712 | 0.779839875 |
| homeostatic | 9dpa | 78.60805153 | 9.183162534 | 43.89560703 | -3.083841324 |
| homeostatic | 9dpa | 30.13073399 | 17.35540976 | 23.74307187 | -0.805506567 |
| homeostatic | 9dpa | 113.0793748 | 87.49587484 | 100.2876248 | -0.379198047 |
| homeostatic | 9dpa | 321.9057511 | 377.8899843 | 349.8978677 | 0.230239268 |
| homeostatic | 9dpa | 32.03188221 | 2.12617304 | 17.07902762 | -3.911689285 |
| homeostatic | 9dpa | 71.74577487 | 22.87487728 | 47.31032608 | -1.654810258 |
| homeostatic | 9dpa | 77.02193716 | 29.75417238 | 53.38805477 | -1.369748938 |
| homeostatic | 9dpa | 88.32446881 | 210.7916063 | 149.5580375 | 1.25351878 |
| homeostatic | 9dpa | 1608.544722 | 1330.752994 | 1469.648858 | -0.27446053 |
| homeostatic | 9dpa | 87.80485608 | 69.87355763 | 78.83920686 | -0.340242876 |
| homeostatic | 9dpa | 25.38940992 | 74.546811 | 49.96811046 | 1.552148266 |
| homeostatic | 9dpa | 104.9831084 | 68.39139983 | 86.68725409 | -0.620992901 |
| homeostatic | 9dpa | 13.67142835 | 29.80551599 | 21.73847217 | 1.105409994 |
| homeostatic | 9dpa | 6743.041453 | 9176.43472 | 7959.738086 | 0.444628163 |
| homeostatic | 9dpa | 93.30567798 | 371.120724 | 232.213201 | 1.992294002 |
| homeostatic | 9dpa | 47.04276105 | 30.86886837 | 38.95581471 | -0.604012962 |
| homeostatic | 9dpa | 492.032936 | 362.0105392 | 427.0217376 | -0.442300124 |
| homeostatic | 9dpa | 67.120715 | 100.6011393 | 83.86092714 | 0.57680134 |
| homeostatic | 9dpa | 124.9506758 | 13.45187791 | 69.20127684 | -3.217232958 |
| homeostatic | 9dpa | 85.59289386 | 60.13415957 | 72.86352672 | -0.516876401 |
| homeostatic | 9dpa | 501.4544894 | 432.8083919 | 467.1314407 | -0.213999663 |
| homeostatic | 9dpa | 175.2603351 | 233.1289791 | 204.1946571 | 0.417598531 |
| homeostatic | 9dpa | 68.21670981 | 6.111964161 | 37.16433698 | -3.495038287 |

| | | | | | |
|---|---|---|---|---|---|
| homeostatic | 9dpa | 748.786428 | 637.4670559 | 693.126742 | -0.234561858 |
| homeostatic | 9dpa | 33.19777854 | 53.15490872 | 43.17634363 | 0.668515133 |
| homeostatic | 9dpa | 27.65028704 | 40.51126557 | 34.08077631 | 0.55860356 |
| homeostatic | 9dpa | 1290.900747 | 1447.071005 | 1368.985876 | 0.166723881 |
| homeostatic | 9dpa | 725.9199895 | 825.9777126 | 775.9488511 | 0.186425041 |
| homeostatic | 9dpa | 246.2785011 | 272.9706444 | 259.6245727 | 0.157480433 |
| homeostatic | 9dpa | 145.1314727 | 96.1448169 | 120.6381448 | -0.595865276 |
| homeostatic | 9dpa | 35.66913711 | 86.62419264 | 61.14666487 | 1.280154432 |
| homeostatic | 9dpa | 493.5947 | 389.3148235 | 441.4547618 | -0.341350212 |
| homeostatic | 9dpa | 465.9058691 | 352.3886028 | 409.1472359 | -0.399778099 |
| homeostatic | 9dpa | 656.3959234 | 717.9053702 | 687.1506468 | 0.12780975 |
| homeostatic | 9dpa | 24.6140266 | 14.0491638 | 19.3315952 | -0.7993076 |
| homeostatic | 9dpa | 358.3396254 | 285.8186321 | 322.0791287 | -0.329383357 |
| homeostatic | 9dpa | 60.35653159 | 12.07135901 | 36.2139453 | -2.309728515 |
| homeostatic | 9dpa | 361.7272008 | 585.2639879 | 473.4955943 | 0.693736717 |
| homeostatic | 9dpa | 61.82308175 | 90.53194573 | 76.17751374 | 0.54262413 |
| homeostatic | 9dpa | 596.8920893 | 525.0877699 | 560.9899296 | -0.184850965 |
| homeostatic | 9dpa | 104.2341092 | 86.70089044 | 95.46749982 | -0.257241945 |
| homeostatic | 9dpa | 28.46538661 | 11.24089375 | 19.85314018 | -1.346054803 |
| homeostatic | 9dpa | 561.9942863 | 477.8393426 | 519.9168144 | -0.23483465 |
| homeostatic | 9dpa | 1625.456748 | 1842.710021 | 1734.083384 | 0.181800938 |
| homeostatic | 9dpa | 21.40093216 | 64.35331891 | 42.87712553 | 1.591518897 |
| homeostatic | 9dpa | 106.655946 | 180.6838432 | 143.6698946 | 0.759038137 |
| homeostatic | 9dpa | 13.73172547 | 37.97760745 | 25.85466646 | 1.474537947 |
| homeostatic | 9dpa | 127.2659905 | 51.99543394 | 89.63071224 | -1.292177966 |
| homeostatic | 9dpa | 259.3944357 | 218.2206093 | 238.8075225 | -0.244582678 |
| homeostatic | 9dpa | 283.069296 | 317.7664334 | 300.4178647 | 0.167400431 |
| homeostatic | 9dpa | 33.93218085 | 60.27753344 | 47.10485715 | 0.833255035 |
| homeostatic | 9dpa | 212.2333882 | 186.7394894 | 199.4864388 | -0.181642011 |
| homeostatic | 9dpa | 31.06996876 | 21.99646446 | 26.53321661 | -0.514237369 |
| homeostatic | 9dpa | 16.06660799 | 40.29832431 | 28.18246615 | 1.320395836 |
| homeostatic | 9dpa | 76.78918584 | 47.7539834 | 62.27158462 | -0.689795407 |
| homeostatic | 9dpa | 19.79018877 | 30.57569867 | 25.18294372 | 0.625355701 |
| homeostatic | 9dpa | 47.48207115 | 27.86509547 | 37.67358331 | -0.762376366 |
| homeostatic | 9dpa | 7.662082822 | 24.00393772 | 15.83301027 | 1.643165208 |
| homeostatic | 9dpa | 1022.738005 | 1377.041548 | 1199.889777 | 0.429546869 |
| homeostatic | 9dpa | 1107.436932 | 748.5202539 | 927.978593 | -0.563745893 |
| homeostatic | 9dpa | 479.5456278 | 615.3024068 | 547.4240173 | 0.359525558 |
| homeostatic | 9dpa | 37.98954907 | 27.23128692 | 32.61041799 | -0.474675652 |
| homeostatic | 9dpa | 21.98203514 | 40.40287716 | 31.19245615 | 0.866384569 |
| homeostatic | 9dpa | 65.77494312 | 12.9639197 | 39.36943141 | -2.33850395 |
| homeostatic | 9dpa | 502.7957025 | 334.4627519 | 418.6292272 | -0.588761786 |
| homeostatic | 9dpa | 32.0787241 | 43.99678725 | 38.03775567 | 0.446752866 |
| homeostatic | 9dpa | 262.2110665 | 209.2908081 | 235.7509373 | -0.328421728 |
| homeostatic | 9dpa | 163.5721244 | 288.2870286 | 225.9295765 | 0.818838931 |

| | | | | | |
|---|---|---|---|---|---|
| homeostatic | 9dpa | 64.23623763 | 83.8828235 | 74.05953057 | 0.389656342 |
| homeostatic | 9dpa | 131.0799882 | 77.08731693 | 104.0836526 | -0.76408287 |
| homeostatic | 9dpa | 603.0619565 | 403.7091911 | 503.3855738 | -0.579746104 |
| homeostatic | 9dpa | 35.20982384 | 24.89057105 | 30.05019745 | -0.479512573 |
| homeostatic | 9dpa | 36.08507107 | 14.88248686 | 25.48377897 | -1.26281142 |
| homeostatic | 9dpa | 118.4657024 | 80.15441908 | 99.31006075 | -0.569953052 |
| homeostatic | 9dpa | 59.82450593 | 45.79285543 | 52.80868068 | -0.404282545 |
| homeostatic | 9dpa | 242.6427136 | 216.4934958 | 229.5681047 | -0.162345378 |
| homeostatic | 9dpa | 107.1651853 | 54.27094545 | 80.71806538 | -0.980633124 |
| homeostatic | 9dpa | 93.97505026 | 59.00851748 | 76.49178387 | -0.669627644 |
| homeostatic | 9dpa | 102.1700631 | 119.7979664 | 110.9840147 | 0.228722887 |
| homeostatic | 9dpa | 43.93507801 | 7.509110809 | 25.72209441 | -2.554267205 |
| homeostatic | 9dpa | 32.99804396 | 15.13302998 | 24.06553697 | -1.127351859 |
| homeostatic | 9dpa | 184.716068 | 260.442929 | 222.5794985 | 0.497300164 |
| homeostatic | 9dpa | 546.2254748 | 499.3422616 | 522.7838682 | -0.131433381 |
| homeostatic | 9dpa | 42.15944677 | 63.11626963 | 52.6378582 | 0.578310108 |
| homeostatic | 9dpa | 594.1269585 | 690.3749902 | 642.2509743 | 0.220265629 |
| homeostatic | 9dpa | 14.17313756 | 27.7346101 | 20.95387383 | 0.957981228 |
| homeostatic | 9dpa | 15.76150258 | 76.15354617 | 45.95752438 | 2.270349448 |
| homeostatic | 9dpa | 580.0906375 | 635.9089136 | 607.9997756 | 0.137990394 |
| homeostatic | 9dpa | 846.614684 | 1087.711951 | 967.1633173 | 0.362018076 |
| homeostatic | 9dpa | 289.5153458 | 241.8210401 | 265.668193 | -0.260340986 |
| homeostatic | 9dpa | 186.6646071 | 128.7694812 | 157.7170441 | -0.540629162 |
| homeostatic | 9dpa | 2043.197652 | 2393.913627 | 2218.55564 | 0.229279139 |
| homeostatic | 9dpa | 754.4527985 | 1048.119722 | 901.2862603 | 0.474977778 |
| homeostatic | 9dpa | 88.68080801 | 62.74370964 | 75.71225882 | -0.490061658 |
| homeostatic | 9dpa | 71.46936631 | 110.5051081 | 90.98723721 | 0.623313543 |
| homeostatic | 9dpa | 285.4441331 | 382.920836 | 334.1824845 | 0.425845495 |
| homeostatic | 9dpa | 31.44486502 | 67.08040473 | 49.26263487 | 1.090693783 |
| homeostatic | 9dpa | 91.76966175 | 111.012266 | 101.3909639 | 0.261342972 |
| homeostatic | 9dpa | 21.42242161 | 197.3667179 | 109.3945698 | 3.200934569 |
| homeostatic | 9dpa | 178.9198167 | 151.9026176 | 165.4112172 | -0.238415585 |
| homeostatic | 9dpa | 45.68588278 | 16.62140629 | 31.15364453 | -1.454145155 |
| homeostatic | 9dpa | 90.63513085 | 75.37686675 | 83.0059988 | -0.27768685 |
| homeostatic | 9dpa | 34.7875714 | 57.22441569 | 46.00599354 | 0.721409404 |
| homeostatic | 9dpa | 11098.28862 | 9832.035651 | 10465.16214 | -0.174531081 |
| homeostatic | 9dpa | 108.6474574 | 92.30095825 | 100.4742078 | -0.24267557 |
| homeostatic | 9dpa | 93.19295842 | 62.44057586 | 77.81676714 | -0.581037904 |
| homeostatic | 9dpa | 106.0621719 | 89.10672917 | 97.58445054 | -0.239661338 |
| homeostatic | 9dpa | 72.00558993 | 93.54096125 | 82.77327559 | 0.375164894 |
| homeostatic | 9dpa | 43.58371437 | 25.67670391 | 34.63020914 | -0.764626546 |
| homeostatic | 9dpa | 134.5446799 | 96.47262638 | 115.5086532 | -0.475116957 |
| homeostatic | 9dpa | 99.52049323 | 150.3633299 | 124.9419116 | 0.59836305 |
| homeostatic | 9dpa | 79.47226766 | 62.94030029 | 71.20628397 | -0.328814839 |
| homeostatic | 9dpa | 775.3103977 | 676.1575118 | 725.7339548 | -0.196839907 |

| | | | | | |
|---|---|---|---|---|---|
| homeostatic | 9dpa | 10.28216921 | 102.1130426 | 56.1976059 | 3.311040673 |
| homeostatic | 9dpa | 158.9315114 | 108.3648962 | 133.6482038 | -0.552704241 |
| homeostatic | 9dpa | 271.9778627 | 131.3705641 | 201.6742134 | -1.04797054 |
| homeostatic | 9dpa | 232.3386544 | 185.2953936 | 208.817024 | -0.332909265 |
| homeostatic | 9dpa | 975.9237805 | 870.9285156 | 923.4261481 | -0.163087614 |
| homeostatic | 9dpa | 65.0929687 | 12.74131212 | 38.91714041 | -2.354010714 |
| homeostatic | 9dpa | 177.5019123 | 113.2947595 | 145.3983359 | -0.645072563 |
| homeostatic | 9dpa | 44.90463463 | 69.59514464 | 57.24988964 | 0.63809773 |
| homeostatic | 9dpa | 128.9411284 | 169.1801874 | 149.0606579 | 0.386689685 |
| homeostatic | 9dpa | 95.5704302 | 336.4206916 | 215.9955609 | 1.815366879 |
| homeostatic | 9dpa | 36.34747787 | 22.16351295 | 29.25549541 | -0.715548269 |
| homeostatic | 9dpa | 205.8060976 | 142.1003016 | 173.9531996 | -0.538556537 |
| homeostatic | 9dpa | 170.4683958 | 47.99830884 | 109.2333523 | -1.828558272 |
| homeostatic | 9dpa | 2571.580718 | 2709.793683 | 2640.6872 | 0.074074348 |
| homeostatic | 9dpa | 78.58675525 | 41.26042297 | 59.92358911 | -0.943015999 |
| homeostatic | 9dpa | 63.79754534 | 80.946901 | 72.37222317 | 0.335843888 |
| homeostatic | 9dpa | 4.992017885 | 73.19428011 | 39.093149 | 3.877373731 |
| homeostatic | 9dpa | 39.54383216 | 26.48054537 | 33.01218877 | -0.566682462 |
| homeostatic | 9dpa | 760.0043915 | 865.2028331 | 812.6036123 | 0.185798728 |
| homeostatic | 9dpa | 97.32734008 | 33.04937198 | 65.18835603 | -1.554506539 |
| homeostatic | 9dpa | 324.9000524 | 241.4778256 | 283.188939 | -0.425065205 |
| homeostatic | 9dpa | 97.94407998 | 209.5674714 | 153.7557757 | 1.097585108 |
| homeostatic | 9dpa | 35.38653222 | 21.07692929 | 28.23173076 | -0.752354384 |
| homeostatic | 9dpa | 138.2204902 | 92.61734451 | 115.4189174 | -0.582198799 |
| homeostatic | 9dpa | 93.91423489 | 28.78865206 | 61.35144348 | -1.710643027 |
| homeostatic | 9dpa | 2216.530386 | 2054.724813 | 2135.627599 | -0.109696369 |
| homeostatic | 9dpa | 265.2965934 | 345.7755112 | 305.5360523 | 0.38256417 |
| homeostatic | 9dpa | 22.55312221 | 32.34069135 | 27.44690678 | 0.507500282 |
| homeostatic | 9dpa | 391.8197008 | 331.0175746 | 361.4186377 | -0.236888696 |
| homeostatic | 9dpa | 64.22292421 | 119.6126459 | 91.91778507 | 0.89284757 |
| homeostatic | 9dpa | 326.3068906 | 382.4584462 | 354.3826684 | 0.225438583 |
| homeostatic | 9dpa | 51.61811837 | 94.26860137 | 72.94335987 | 0.867243003 |
| homeostatic | 9dpa | 17.54733741 | 99.36287712 | 58.45510726 | 2.500506559 |
| homeostatic | 9dpa | 178.1651876 | 95.26061305 | 136.7129003 | -0.905338584 |
| homeostatic | 9dpa | 353.678672 | 399.2426031 | 376.4606375 | 0.173861743 |
| homeostatic | 9dpa | 155.7608749 | 235.7400823 | 195.7504786 | 0.5980649 |
| homeostatic | 9dpa | 116.1204232 | 156.6533235 | 136.3868733 | 0.434427366 |
| homeostatic | 9dpa | 38.54508373 | 2.671465465 | 20.6082746 | -3.821481323 |
| homeostatic | 9dpa | 68.35227204 | 28.68139245 | 48.51683224 | -1.248827 |
| homeostatic | 9dpa | 88.05090899 | 59.11498225 | 73.58294562 | -0.561374579 |
| homeostatic | 9dpa | 7.233556333 | 64.36723534 | 35.80039583 | 3.157248145 |
| homeostatic | 9dpa | 122.251732 | 41.00399633 | 81.62786417 | -1.572784921 |
| homeostatic | 9dpa | 28.01577365 | 51.47410024 | 39.74493695 | 0.878417888 |
| homeostatic | 9dpa | 38.54485172 | 122.4820603 | 80.51345598 | 1.668573003 |
| homeostatic | 9dpa | 112.2711642 | 244.7979606 | 178.5345624 | 1.124697197 |

| | | | | | |
|---|---|---|---|---|---|
| homeostatic | 9dpa | 342.9737777 | 475.8951792 | 409.4344784 | 0.472762391 |
| homeostatic | 9dpa | 39.57569177 | 22.82135115 | 31.19852146 | -0.79051043 |
| homeostatic | 9dpa | 39.79536139 | 63.12917796 | 51.46226967 | 0.675033842 |
| homeostatic | 9dpa | 146.3103987 | 112.4190173 | 129.364708 | -0.375113212 |
| homeostatic | 9dpa | 609.1983033 | 680.4380423 | 644.8181728 | 0.160872741 |
| homeostatic | 9dpa | 232.6385333 | 118.0355878 | 175.3370606 | -0.981416639 |
| homeostatic | 9dpa | 95.26483342 | 64.28460972 | 79.77472157 | -0.568909701 |
| homeostatic | 9dpa | 61.66123349 | 38.63800898 | 50.14962124 | -0.677364782 |
| homeostatic | 9dpa | 556.2055696 | 497.0675992 | 526.6365844 | -0.160447255 |
| homeostatic | 9dpa | 100.0981411 | 197.2790911 | 148.6886161 | 0.980284997 |
| homeostatic | 9dpa | 5.338634632 | 47.0819997 | 26.21031717 | 3.134547567 |
| homeostatic | 9dpa | 255.2468249 | 210.8244081 | 233.0356165 | -0.277664214 |
| homeostatic | 9dpa | 69.97200207 | 96.49365861 | 83.23283034 | 0.46246078 |
| homeostatic | 9dpa | 1084.027885 | 909.542732 | 996.7853087 | -0.253061384 |
| homeostatic | 9dpa | 87.22108959 | 110.4080927 | 98.81459113 | 0.344262851 |
| homeostatic | 9dpa | 156.2241315 | 234.7453232 | 195.4847274 | 0.588052798 |
| homeostatic | 9dpa | 23.38481216 | 208.0303584 | 115.7075853 | 3.153309583 |
| homeostatic | 9dpa | 129.1546177 | 55.5577568 | 92.35618723 | -1.216910513 |
| homeostatic | 9dpa | 34.57524582 | 55.93102635 | 45.25313608 | 0.693396392 |
| homeostatic | 9dpa | 100.7668765 | 55.20382052 | 77.98534853 | -0.871608915 |
| homeostatic | 9dpa | 51.31854262 | 8.933847132 | 30.12619487 | -2.528920865 |
| homeostatic | 9dpa | 18.26610284 | 47.28832162 | 32.77721223 | 1.376026328 |
| homeostatic | 9dpa | 19.92445215 | 5.296994441 | 12.6107233 | -1.909870335 |
| homeostatic | 9dpa | 1561.878397 | 802.7946246 | 1182.336511 | -0.959805317 |
| homeostatic | 9dpa | 848.7026373 | 682.0457705 | 765.3742039 | -0.314183605 |
| homeostatic | 9dpa | 112.7701893 | 168.2800544 | 140.5251219 | 0.580548437 |
| homeostatic | 9dpa | 628.3845049 | 517.8027536 | 573.0936292 | -0.282132688 |
| homeostatic | 9dpa | 435.776937 | 389.7268201 | 412.7518785 | -0.164598684 |
| homeostatic | 9dpa | 101.0353096 | 67.38299574 | 84.2091527 | -0.58679679 |
| homeostatic | 9dpa | 127.3252423 | 63.84099606 | 95.58311917 | -1.000525385 |
| homeostatic | 9dpa | 88.12504479 | 17.43170812 | 52.77837645 | -2.329632993 |
| homeostatic | 9dpa | 873.1783403 | 713.5565303 | 793.3674353 | -0.292862438 |
| homeostatic | 9dpa | 21.06349592 | 42.3882986 | 31.72589726 | 1.017244633 |
| homeostatic | 9dpa | 43.6198789 | 23.61814462 | 33.61901176 | -0.881393811 |
| homeostatic | 9dpa | 969.3897406 | 658.8569572 | 814.1233489 | -0.558347355 |
| homeostatic | 9dpa | 28.77351448 | 50.55350871 | 39.66351159 | 0.811314886 |
| homeostatic | 9dpa | 104.4636882 | 36.71861685 | 70.59115252 | -1.510532727 |
| homeostatic | 9dpa | 241.8310898 | 64.77876424 | 153.304927 | -1.90349733 |
| homeostatic | 9dpa | 45.49504901 | 14.38403144 | 29.93954022 | -1.667763699 |
| homeostatic | 9dpa | 376.9421088 | 439.5357044 | 408.2389066 | 0.221127169 |
| homeostatic | 9dpa | 57.04799074 | 32.82648444 | 44.93723759 | -0.808335563 |
| homeostatic | 9dpa | 118.684815 | 86.63914239 | 102.6619787 | -0.453147047 |
| homeostatic | 9dpa | 36.38600637 | 22.51186365 | 29.44893501 | -0.700745145 |
| homeostatic | 9dpa | 312.5313074 | 354.007285 | 333.2692962 | 0.174168608 |
| homeostatic | 9dpa | 997.5160193 | 1537.140418 | 1267.328219 | 0.623500773 |

| | | | | | |
|---|---|---|---|---|---|
| homeostatic | 9dpa | 126.7159828 | 90.92220101 | 108.8190919 | -0.475833819 |
| homeostatic | 9dpa | 63.7430949 | 2.030472137 | 32.88678352 | -4.976777212 |
| homeostatic | 9dpa | 114.7174658 | 82.88688683 | 98.80217631 | -0.478256124 |
| homeostatic | 9dpa | 17303.06563 | 20262.33772 | 18782.70168 | 0.227685405 |
| homeostatic | 9dpa | 529.6256079 | 378.8663657 | 454.2459868 | -0.483813192 |
| homeostatic | 9dpa | 11.6935236 | 34.6747485 | 23.18413605 | 1.579212534 |
| homeostatic | 9dpa | 481.2691806 | 627.8616307 | 554.5654057 | 0.382388649 |
| homeostatic | 9dpa | 32.14892069 | 18.4879425 | 25.31843159 | -0.774323213 |
| homeostatic | 9dpa | 25.37268208 | 46.81850641 | 36.09559425 | 0.879014404 |
| homeostatic | 9dpa | 91.19147661 | 116.1457896 | 103.6686331 | 0.359360887 |
| homeostatic | 9dpa | 243.3480641 | 277.2901871 | 260.3191256 | 0.183819655 |
| homeostatic | 9dpa | 268.7201045 | 305.4873549 | 287.1037297 | 0.183262666 |
| homeostatic | 9dpa | 288.4411128 | 378.4498566 | 333.4454847 | 0.392532296 |
| homeostatic | 9dpa | 65.93786252 | 93.88634154 | 79.91210203 | 0.507891032 |
| homeostatic | 9dpa | 634.8243136 | 554.4921041 | 594.6582088 | -0.196226608 |
| homeostatic | 9dpa | 1665.156903 | 1941.703661 | 1803.430282 | 0.222825477 |
| homeostatic | 9dpa | 225.4978512 | 171.6203423 | 198.5590968 | -0.392439375 |
| homeostatic | 9dpa | 467.4238169 | 328.774809 | 398.099313 | -0.510305992 |
| homeostatic | 9dpa | 8.270835204 | 73.70662217 | 40.98872869 | 3.153604925 |
| homeostatic | 9dpa | 154.2951851 | 182.107698 | 168.2014415 | 0.232108102 |
| homeostatic | 9dpa | 350.5471034 | 431.4815706 | 391.014337 | 0.298201842 |
| homeostatic | 9dpa | 13.05868724 | 35.7078721 | 24.38327967 | 1.451371352 |
| homeostatic | 9dpa | 26.18632403 | 103.7672982 | 64.97681111 | 1.98664812 |
| homeostatic | 9dpa | 326.901149 | 286.8196641 | 306.8604065 | -0.193457388 |
| homeostatic | 9dpa | 91.67246376 | 51.57772728 | 71.62509552 | -0.823855172 |
| homeostatic | 9dpa | 73.98522082 | 50.28172403 | 62.13347242 | -0.570220403 |
| homeostatic | 9dpa | 107.5613922 | 48.96457334 | 78.26298276 | -1.135822123 |
| homeostatic | 9dpa | 543.2169895 | 839.7720004 | 691.4944949 | 0.627627296 |
| homeostatic | 9dpa | 36.52390849 | 20.03011977 | 28.27701413 | -0.857939534 |
| homeostatic | 9dpa | 12.4827741 | 28.27273727 | 20.37775568 | 1.187743802 |
| homeostatic | 9dpa | 106.4208685 | 60.56434855 | 83.49260851 | -0.810371788 |
| homeostatic | 9dpa | 2419.914051 | 2822.267937 | 2621.090994 | 0.222335302 |
| homeostatic | 9dpa | 47.26748346 | 81.95089409 | 64.60918877 | 0.792377846 |
| homeostatic | 9dpa | 37.65128026 | 17.46232294 | 27.5568016 | -1.128719728 |
| homeostatic | 9dpa | 330.028616 | 251.578683 | 290.8036495 | -0.389685907 |
| homeostatic | 9dpa | 14.37718455 | 25.25497942 | 19.81608199 | 0.824191888 |
| homeostatic | 9dpa | 139.6231435 | 95.83116482 | 117.7271541 | -0.541192117 |
| homeostatic | 9dpa | 555.8794219 | 325.2466927 | 440.5630573 | -0.77346666 |
| homeostatic | 9dpa | 538.9466301 | 459.7611607 | 499.3538954 | -0.230894977 |
| homeostatic | 9dpa | 108.5127649 | 92.38647553 | 100.4496202 | -0.242270075 |
| homeostatic | 9dpa | 456.2261507 | 520.630673 | 488.4284119 | 0.195002107 |
| homeostatic | 9dpa | 225.5447905 | 192.9238214 | 209.234306 | -0.229031142 |
| homeostatic | 9dpa | 794.2818148 | 715.7693513 | 755.0255831 | -0.148736208 |
| homeostatic | 9dpa | 265.5292891 | 308.5806261 | 287.0549576 | 0.218035032 |
| homeostatic | 9dpa | 47.38385074 | 14.7841774 | 31.08401407 | -1.676208307 |

| | | | | | |
|---|---|---|---|---|---|
| homeostatic | 9dpa | 92.3781296 | 119.5153436 | 105.9467366 | 0.372069819 |
| homeostatic | 9dpa | 116.6719357 | 83.31306192 | 99.99249881 | -0.491111979 |
| homeostatic | 9dpa | 65.59572785 | 217.9314507 | 141.7635893 | 1.730845024 |
| homeostatic | 9dpa | 7.330499101 | 34.04271791 | 20.68660851 | 2.219095244 |
| homeostatic | 9dpa | 94.68836392 | 56.3461036 | 75.51723376 | -0.757147913 |
| homeostatic | 9dpa | 104.9091511 | 77.78221407 | 91.34568259 | -0.4324151 |
| homeostatic | 9dpa | 274.6778707 | 242.9697568 | 258.8238138 | -0.176495861 |
| homeostatic | 9dpa | 1131.624705 | 1049.792675 | 1090.70869 | -0.110270057 |
| homeostatic | 9dpa | 39.48043705 | 129.2508824 | 84.36565971 | 1.712101799 |
| homeostatic | 9dpa | 39.48043705 | 129.2508824 | 84.36565971 | 1.712101799 |
| homeostatic | 9dpa | 50.47806388 | 67.91563884 | 59.19685136 | 0.428068865 |
| homeostatic | 9dpa | 261.5267909 | 310.1382159 | 285.8325034 | 0.2443315 |
| homeostatic | 9dpa | 51.87968165 | 30.96401038 | 41.42184601 | -0.739866123 |
| homeostatic | 9dpa | 514.1297197 | 391.473991 | 452.8018553 | -0.396538392 |
| homeostatic | 9dpa | 396.9679317 | 360.5993966 | 378.7836642 | -0.132871839 |
| homeostatic | 9dpa | 4.058985148 | 57.99696234 | 31.02797374 | 3.828176828 |
| homeostatic | 9dpa | 249.2428482 | 206.3174415 | 227.7801448 | -0.274034233 |
| homeostatic | 9dpa | 19.99529988 | 38.74535727 | 29.37032857 | 0.948664655 |
| homeostatic | 9dpa | 103.4515238 | 184.177691 | 143.8146074 | 0.830614055 |
| homeostatic | 9dpa | 123.7628802 | 163.1049394 | 143.4339098 | 0.401455337 |
| homeostatic | 9dpa | 23.17019957 | 59.8592176 | 41.51470859 | 1.370453388 |
| homeostatic | 9dpa | 941.9007922 | 838.5163828 | 890.2085875 | -0.16639549 |
| homeostatic | 9dpa | 24.54193556 | 82.35604657 | 53.44899107 | 1.750174803 |
| homeostatic | 9dpa | 1585.261379 | 1804.706555 | 1694.983967 | 0.187348556 |
| homeostatic | 9dpa | 98.76726156 | 64.58183463 | 81.6745481 | -0.613512695 |
| homeostatic | 9dpa | 481.7928736 | 408.4221023 | 445.1074879 | -0.235872264 |
| homeostatic | 9dpa | 58.86852424 | 93.31012449 | 76.08932437 | 0.670582403 |
| homeostatic | 9dpa | 73.53954519 | 36.27285648 | 54.90620083 | -1.015884334 |
| homeostatic | 9dpa | 68.11915877 | 48.66444439 | 58.39180158 | -0.484207562 |
| homeostatic | 9dpa | 41.4453006 | 69.37204801 | 55.4086743 | 0.740855374 |
| homeostatic | 9dpa | 102.5011353 | 35.68356139 | 69.09234835 | -1.523089005 |
| homeostatic | 9dpa | 89.09036484 | 63.98876468 | 76.53956476 | -0.472471994 |
| homeostatic | 9dpa | 144.853151 | 14.55968476 | 79.7064179 | -3.308936638 |
| homeostatic | 9dpa | 106.0133664 | 56.00685819 | 81.01011232 | -0.916186468 |
| homeostatic | 9dpa | 234.096353 | 282.481067 | 258.28871 | 0.269141226 |
| homeostatic | 9dpa | 32.36648444 | 4.25234608 | 18.30941526 | -2.926223267 |
| homeostatic | 9dpa | 8.068197449 | 63.90050333 | 35.98435039 | 2.988651328 |
| homeostatic | 9dpa | 193.9630627 | 243.713905 | 218.8384839 | 0.331709491 |
| homeostatic | 9dpa | 80.35220637 | 101.9536654 | 91.15293588 | 0.345153207 |
| homeostatic | 9dpa | 47.95661885 | 31.3297862 | 39.64320252 | -0.597617439 |
| homeostatic | 9dpa | 271.3859012 | 216.9884582 | 244.1871797 | -0.323137363 |
| homeostatic | 9dpa | 344.1161909 | 390.6070332 | 367.361612 | 0.185048036 |
| homeostatic | 9dpa | 89.35493244 | 148.5453537 | 118.9501431 | 0.731205756 |
| homeostatic | 9dpa | 2683.277527 | 3039.865013 | 2861.57127 | 0.179985982 |
| homeostatic | 9dpa | 44.03984822 | 72.14851167 | 58.09417995 | 0.710756684 |

| | | | | | |
|---|---|---|---|---|---|
| homeostatic | 9dpa | 29.97580389 | 12.56432429 | 21.27006409 | -1.230163814 |
| homeostatic | 9dpa | 48.27875572 | 30.8198302 | 39.54929296 | -0.651477803 |
| homeostatic | 9dpa | 44.55812009 | 25.73015632 | 35.14413821 | -0.794558235 |
| homeostatic | 9dpa | 2032.382076 | 2287.504596 | 2159.943336 | 0.171481302 |
| homeostatic | 9dpa | 122.0366107 | 57.89468128 | 89.96564601 | -1.073344559 |
| homeostatic | 9dpa | 122.0366107 | 57.89468128 | 89.96564601 | -1.073344559 |
| homeostatic | 9dpa | 122.0366107 | 57.89468128 | 89.96564601 | -1.073344559 |
| homeostatic | 9dpa | 122.0366107 | 57.89468128 | 89.96564601 | -1.073344559 |
| homeostatic | 9dpa | 1575.018262 | 1362.583894 | 1468.801078 | -0.20933863 |
| homeostatic | 9dpa | 91.33539455 | 120.7856021 | 106.0604983 | 0.396756267 |
| homeostatic | 9dpa | 11159.29891 | 14175.91871 | 12667.60881 | 0.345140243 |
| homeostatic | 9dpa | 656.7374768 | 759.5703358 | 708.1539063 | 0.211904448 |
| homeostatic | 9dpa | 90.82869118 | 75.58154522 | 83.2051182 | -0.274700515 |
| homeostatic | 9dpa | 155.3008965 | 124.0080496 | 139.654473 | -0.325001238 |
| homeostatic | 9dpa | 165.1632146 | 114.4126546 | 139.7879346 | -0.533458349 |
| homeostatic | 9dpa | 33.56906603 | 24.85743721 | 29.21325162 | -0.429970571 |
| homeostatic | 9dpa | 129.1031771 | 92.56816276 | 110.83567 | -0.47623829 |
| homeostatic | 9dpa | 136.2855136 | 37.63579946 | 86.96065655 | -1.855351641 |
| homeostatic | 9dpa | 316.7189149 | 452.2763096 | 384.4976123 | 0.515594781 |
| homeostatic | 9dpa | 55.8272414 | 111.6255258 | 83.72638359 | 1.004341886 |
| homeostatic | 9dpa | 24088.44594 | 28983.0463 | 26535.74612 | 0.26684934 |
| homeostatic | 9dpa | 554.5603128 | 451.1730744 | 502.8666936 | -0.296042486 |
| homeostatic | 9dpa | 82.66973681 | 26.82378585 | 54.74676133 | -1.626068541 |
| homeostatic | 9dpa | 173.9558197 | 141.4600437 | 157.7079317 | -0.301120338 |
| homeostatic | 9dpa | 213.7826185 | 280.0576211 | 246.9201198 | 0.391622964 |
| homeostatic | 9dpa | 107.2955775 | 257.0878157 | 182.1916966 | 1.259237432 |
| homeostatic | 9dpa | 190.1897476 | 119.7965156 | 154.9931316 | -0.672492146 |
| homeostatic | 9dpa | 102.312563 | 83.38537791 | 92.84897047 | -0.300909669 |
| homeostatic | 9dpa | 64.77077478 | 10.97644576 | 37.87361027 | -2.55542336 |
| homeostatic | 9dpa | 2036.601897 | 1348.551196 | 1692.576547 | -0.595091001 |
| homeostatic | 9dpa | 183.0689974 | 155.261142 | 169.1650697 | -0.248306865 |
| homeostatic | 9dpa | 99.46657606 | 70.13020169 | 84.79838887 | -0.507961936 |
| homeostatic | 9dpa | 53.33976514 | 97.86175068 | 75.60075791 | 0.878875016 |
| homeostatic | 9dpa | 214.4216821 | 128.7026424 | 171.5621622 | -0.734116466 |
| homeostatic | 9dpa | 329.0641635 | 366.9823607 | 348.0232621 | 0.156797277 |
| homeostatic | 9dpa | 41.3372334 | 56.77334129 | 49.05528735 | 0.444451253 |
| homeostatic | 9dpa | 106.7922425 | 44.52167666 | 75.65695957 | -1.264960135 |
| homeostatic | 9dpa | 22.96160816 | 51.08152258 | 37.02156537 | 1.151605641 |
| homeostatic | 9dpa | 114.9402036 | 140.1306725 | 127.5354381 | 0.281127156 |
| homeostatic | 9dpa | 441.2729996 | 379.5609413 | 410.4169704 | -0.218060716 |
| homeostatic | 9dpa | 319.0103615 | 437.8520038 | 378.4311826 | 0.458161317 |
| homeostatic | 9dpa | 30.28344523 | 70.45479768 | 50.36912146 | 1.219498045 |
| homeostatic | 9dpa | 175.9539562 | 153.0360638 | 164.49501 | -0.200098686 |
| homeostatic | 9dpa | 1159.558793 | 1015.496158 | 1087.527475 | -0.19192195 |
| homeostatic | 9dpa | 57.96924209 | 18.74738198 | 38.35831204 | -1.622301858 |

| | | | | | |
|---|---|---|---|---|---|
| homeostatic | 9dpa | 50.6288135 | 31.67838402 | 41.15359876 | -0.687975783 |
| homeostatic | 9dpa | 173.0312929 | 211.463434 | 192.2473635 | 0.289900566 |
| homeostatic | 9dpa | 89.53244031 | 161.3600734 | 125.4462568 | 0.848497588 |
| homeostatic | 9dpa | 322.7089229 | 215.5129909 | 269.1109569 | -0.586890405 |
| homeostatic | 9dpa | 80.8774316 | 49.15245859 | 65.0149451 | -0.703615126 |
| homeostatic | 9dpa | 886.985811 | 1089.540776 | 988.2632933 | 0.297862067 |
| homeostatic | 9dpa | 42.4895495 | 27.08683796 | 34.78819373 | -0.643804141 |
| homeostatic | 9dpa | 60.55521476 | 119.0315088 | 89.79336177 | 0.972056402 |
| homeostatic | 9dpa | 827.7630887 | 1029.630379 | 928.6967341 | 0.315527749 |
| homeostatic | 9dpa | 50.32313619 | 28.863163 | 39.5931496 | -0.797984052 |
| homeostatic | 9dpa | 10439.77229 | 11964.63234 | 11202.20231 | 0.196877065 |
| homeostatic | 9dpa | 71.31125316 | 23.33765961 | 47.32445639 | -1.615808409 |
| homeostatic | 9dpa | 320.8258738 | 276.7025943 | 298.7642341 | -0.214421539 |
| homeostatic | 9dpa | 961.7014427 | 1063.90643 | 1012.803936 | 0.148972726 |
| homeostatic | 9dpa | 44.47864125 | 9.746267828 | 27.11245454 | -2.180145861 |
| homeostatic | 9dpa | 29.68529838 | 19.51412025 | 24.59970931 | -0.580853232 |
| homeostatic | 9dpa | 57.8608737 | 39.88655074 | 48.87371222 | -0.530937137 |
| homeostatic | 9dpa | 60.50361575 | 91.75532815 | 76.12947195 | 0.606482827 |
| homeostatic | 9dpa | 45.9468545 | 65.12719454 | 55.53702452 | 0.514742164 |
| homeostatic | 9dpa | 108.1545028 | 77.28399035 | 92.71924659 | -0.486015006 |
| homeostatic | 9dpa | 1646.805125 | 1821.108994 | 1733.95706 | 0.144785189 |
| homeostatic | 9dpa | 812.8186799 | 745.029131 | 778.9239054 | -0.122143244 |
| homeostatic | 9dpa | 809.1215002 | 880.0237706 | 844.5726354 | 0.120580145 |
| homeostatic | 9dpa | 39.93097037 | 211.5661666 | 125.7485685 | 2.405933688 |
| homeostatic | 9dpa | 2247.973546 | 1629.79862 | 1938.886083 | -0.464276183 |
| homeostatic | 9dpa | 31.22970303 | 17.68883893 | 24.45927098 | -0.826126979 |
| homeostatic | 9dpa | 760.8274099 | 435.5159832 | 598.1716966 | -0.804106362 |
| homeostatic | 9dpa | 31.40529389 | 21.14352456 | 26.27440922 | -0.546240397 |
| homeostatic | 9dpa | 217.567516 | 125.4609297 | 171.5142228 | -0.793138933 |
| homeostatic | 9dpa | 771.6340105 | 403.5536443 | 587.5938274 | -0.936189576 |
| homeostatic | 9dpa | 24.59521496 | 13.24424714 | 18.91973105 | -0.885689969 |
| homeostatic | 9dpa | 345.400936 | 450.8551596 | 398.1280478 | 0.38675979 |
| homeostatic | 9dpa | 71.55136666 | 33.89357507 | 52.72247087 | -1.084426606 |
| homeostatic | 9dpa | 44.37209226 | 28.92564817 | 36.64887021 | -0.615130506 |
| homeostatic | 9dpa | 171.313372 | 199.6516846 | 185.4825283 | 0.217187416 |
| homeostatic | 9dpa | 759.1551082 | 942.5438775 | 850.8494929 | 0.313487545 |
| homeostatic | 9dpa | 394.8741787 | 349.3403413 | 372.10726 | -0.181595856 |
| homeostatic | 9dpa | 160.528598 | 127.3730325 | 143.9508153 | -0.33128331 |
| homeostatic | 9dpa | 57.66917522 | 73.78195536 | 65.72556529 | 0.360948907 |
| homeostatic | 9dpa | 175.163075 | 226.8914045 | 201.0272397 | 0.371641015 |
| homeostatic | 9dpa | 167.7229786 | 145.5149694 | 156.618974 | -0.20682388 |
| homeostatic | 9dpa | 288.0540074 | 199.0613116 | 243.5576595 | -0.537164983 |
| homeostatic | 9dpa | 160.0450321 | 73.17970545 | 116.6123688 | -1.12861133 |
| homeostatic | 9dpa | 78.23131114 | 14.23898965 | 46.2351504 | -2.465471587 |
| homeostatic | 9dpa | 68.49687219 | 49.25430516 | 58.87558867 | -0.49183755 |

| | | | | | |
|---|---|---|---|---|---|
| homeostatic | 9dpa | 89.60296824 | 35.90938509 | 62.75617666 | -1.312317412 |
| homeostatic | 9dpa | 82.86481317 | 55.48875341 | 69.17678329 | -0.577326576 |
| homeostatic | 9dpa | 57.6672346 | 95.27138597 | 76.46931029 | 0.722597452 |
| homeostatic | 9dpa | 474.0281669 | 535.2260356 | 504.6271012 | 0.17698488 |
| homeostatic | 9dpa | 136.3889947 | 12.82054412 | 74.6047694 | -3.409936922 |
| homeostatic | 9dpa | 308.9090344 | 406.8678 | 357.8884172 | 0.398823896 |
| homeostatic | 9dpa | 601.1016885 | 724.4183413 | 662.7600149 | 0.269984571 |
| homeostatic | 9dpa | 709.3060187 | 600.5468481 | 654.9264334 | -0.241222274 |
| homeostatic | 9dpa | 66.57338209 | 92.60064068 | 79.58701139 | 0.470053576 |
| homeostatic | 9dpa | 41690.54855 | 47678.73574 | 44684.64214 | 0.193670579 |
| homeostatic | 9dpa | 180.5101885 | 241.4300308 | 210.9701096 | 0.419485982 |
| homeostatic | 9dpa | 668.7981532 | 977.961428 | 823.3797906 | 0.548782079 |
| homeostatic | 9dpa | 11113.27316 | 9963.884107 | 10538.57863 | -0.157342769 |
| homeostatic | 9dpa | 691.6371 | 610.3099864 | 650.9735432 | -0.1804821 |
| homeostatic | 9dpa | 33.14749209 | 3.613551805 | 18.38052195 | -3.206285363 |
| homeostatic | 9dpa | 71.57770273 | 34.43721898 | 53.00746086 | -1.058112028 |
| homeostatic | 9dpa | 45.86474294 | 29.2285412 | 37.54664207 | -0.66485649 |
| homeostatic | 9dpa | 166.2072687 | 137.8044351 | 152.0058519 | -0.271881038 |
| homeostatic | 9dpa | 30.57414403 | 54.45708764 | 42.51561583 | 0.830452599 |
| homeostatic | 9dpa | 671.95755 | 622.5977664 | 647.2776582 | -0.106798238 |
| homeostatic | 9dpa | 884.4034927 | 824.1838145 | 854.2936536 | -0.100475232 |
| homeostatic | 9dpa | 54.38921154 | 109.882888 | 82.13604977 | 1.014347395 |
| homeostatic | 9dpa | 21.44879483 | 68.79913 | 45.12396242 | 1.679124228 |
| homeostatic | 9dpa | 21.44879483 | 68.79913 | 45.12396242 | 1.679124228 |
| homeostatic | 9dpa | 334.846931 | 301.3864913 | 318.1167112 | -0.153000029 |
| homeostatic | 9dpa | 308.5509524 | 206.5920883 | 257.5715204 | -0.5768967 |
| homeostatic | 9dpa | 71.83478028 | 116.7050313 | 94.2699058 | 0.702046762 |
| homeostatic | 9dpa | 157.7051286 | 121.9581025 | 139.8316155 | -0.373099649 |
| homeostatic | 9dpa | 82.17956873 | 66.98748043 | 74.58352458 | -0.290669594 |
| homeostatic | 9dpa | 1266.401026 | 1018.402727 | 1142.401876 | -0.315738203 |
| homeostatic | 9dpa | 152.6501811 | 88.70424343 | 120.6772123 | -0.785177557 |
| homeostatic | 9dpa | 38.77766609 | 22.14038634 | 30.45902622 | -0.808741128 |
| homeostatic | 9dpa | 36.93906092 | 48.48468602 | 42.71187347 | 0.404519702 |
| homeostatic | 9dpa | 1355.591366 | 625.3656892 | 990.4785278 | -1.116687355 |
| homeostatic | 9dpa | 87.21698882 | 59.18262461 | 73.19980671 | -0.571487547 |
| homeostatic | 9dpa | 1159.523786 | 1025.61895 | 1092.571368 | -0.174451353 |
| homeostatic | 9dpa | 16.04009206 | 79.68645563 | 47.86327385 | 2.307928438 |
| homeostatic | 9dpa | 75.5966742 | 226.8733581 | 151.2350162 | 1.584877205 |
| homeostatic | 9dpa | 58.11402081 | 11.67548837 | 34.89475459 | -2.319185372 |
| homeostatic | 9dpa | 77.84787003 | 61.66521522 | 69.75654263 | -0.331702081 |
| homeostatic | 9dpa | 81.45135184 | 21.05390765 | 51.25262975 | -1.95375991 |
| homeostatic | 9dpa | 145.8753603 | 25.63102784 | 85.75319408 | -2.509100638 |
| homeostatic | 9dpa | 65.98475909 | 108.7763166 | 87.38053785 | 0.714097337 |
| homeostatic | 9dpa | 127.10597 | 102.7419399 | 114.923955 | -0.31514558 |
| homeostatic | 9dpa | 182.7843256 | 254.9163956 | 218.8503606 | 0.475700509 |

| | | | | | |
|---|---|---|---|---|---|
| homeostatic | 9dpa | 98.80536066 | 77.52282083 | 88.16409074 | -0.353027226 |
| homeostatic | 9dpa | 17.71227547 | 52.10699063 | 34.90963305 | 1.554034834 |
| homeostatic | 9dpa | 59.71291252 | 7.559726365 | 33.63631944 | -2.980790682 |
| homeostatic | 9dpa | 42.60782994 | 19.52049831 | 31.06416413 | -1.124580689 |
| homeostatic | 9dpa | 26.94979551 | 132.8988357 | 79.92431559 | 2.304026055 |
| homeostatic | 9dpa | 51.49753412 | 35.13354011 | 43.31553712 | -0.537776936 |
| homeostatic | 9dpa | 52.01893677 | 77.33043849 | 64.67468763 | 0.563718833 |
| homeostatic | 9dpa | 329.3561531 | 407.7281149 | 368.542134 | 0.309319416 |
| homeostatic | 9dpa | 1676.396614 | 1784.730485 | 1730.563549 | 0.093219843 |
| homeostatic | 9dpa | 179.0557787 | 154.0520954 | 166.5539371 | -0.225378465 |
| homeostatic | 9dpa | 8.045336029 | 39.95286141 | 23.99909872 | 2.307406588 |
| homeostatic | 9dpa | 62.41532641 | 84.05245086 | 73.23388863 | 0.437615989 |
| homeostatic | 9dpa | 172.7810944 | 121.9755212 | 147.3783078 | -0.499341941 |
| homeostatic | 9dpa | 84.86204934 | 157.2941388 | 121.0780941 | 0.893011915 |
| homeostatic | 9dpa | 100.1303399 | 162.4715809 | 131.3009604 | 0.694176042 |
| homeostatic | 9dpa | 69.22011021 | 8.556749826 | 38.88843002 | -3.029079374 |
| homeostatic | 9dpa | 434.6438583 | 368.2921394 | 401.4679988 | -0.242213943 |
| homeostatic | 9dpa | 34.1279655 | 169.2450779 | 101.6865217 | 2.308635819 |
| homeostatic | 9dpa | 95.13065757 | 78.10205523 | 86.6163564 | -0.295492671 |
| homeostatic | 9dpa | 66.44407235 | 110.9475733 | 88.69582282 | 0.735210634 |
| homeostatic | 9dpa | 4788.043155 | 5242.876525 | 5015.45984 | 0.131401911 |
| homeostatic | 9dpa | 55.22064851 | 30.22915876 | 42.72490364 | -0.863945643 |
| homeostatic | 9dpa | 74.61567859 | 37.7720961 | 56.19388735 | -0.982783818 |
| homeostatic | 9dpa | 123.5792314 | 99.49960127 | 111.5394163 | -0.304084079 |
| homeostatic | 9dpa | 80.6718587 | 163.0873706 | 121.8796147 | 1.015753653 |
| homeostatic | 9dpa | 90.22690182 | 28.77209573 | 59.49949878 | -1.641558447 |
| homeostatic | 9dpa | 127.3219817 | 82.98851698 | 105.1552493 | -0.619947102 |
| homeostatic | 9dpa | 185.4245324 | 157.4736982 | 171.4491153 | -0.23869213 |
| homeostatic | 9dpa | 596.6919813 | 551.2250253 | 573.9585033 | -0.118525164 |
| homeostatic | 9dpa | 121.623103 | 92.86815853 | 107.2456308 | -0.400465221 |
| homeostatic | 9dpa | 2568.801322 | 854.1152134 | 1711.458268 | -1.58872669 |
| homeostatic | 9dpa | 111.2319085 | 68.81367668 | 90.02279258 | -0.697305937 |
| homeostatic | 9dpa | 468.9950384 | 524.6432188 | 496.8191286 | 0.159372433 |
| homeostatic | 9dpa | 138.9291601 | 173.7821483 | 156.3556542 | 0.318095514 |
| homeostatic | 9dpa | 101.7741992 | 169.0237119 | 135.3989555 | 0.732402923 |
| homeostatic | 9dpa | 43.19653984 | 32.83469858 | 38.01561921 | -0.391665958 |
| homeostatic | 9dpa | 38.82496889 | 64.86890522 | 51.84693705 | 0.733605405 |
| homeostatic | 9dpa | 112.3889085 | 54.99227353 | 83.690591 | -1.03342476 |
| homeostatic | 9dpa | 630.7960865 | 571.7357869 | 601.2659367 | -0.144465492 |
| homeostatic | 9dpa | 16.24271163 | 71.32006841 | 43.78139002 | 2.1313822 |
| homeostatic | 9dpa | 1846.429241 | 1472.648595 | 1659.538918 | -0.326278574 |
| homeostatic | 9dpa | 57.17843541 | 19.33635924 | 38.25739732 | -1.56231007 |
| homeostatic | 9dpa | 105.35099 | 82.93423249 | 94.14261122 | -0.344838833 |
| homeostatic | 9dpa | 72.50641582 | 106.1754295 | 89.34092266 | 0.555370916 |
| homeostatic | 9dpa | 859.0978797 | 718.9797594 | 789.0388196 | -0.256710262 |

| | | | | | |
|---|---|---|---|---|---|
| homeostatic | 9dpa | 96.63152579 | 68.94641117 | 82.78896848 | -0.488416306 |
| homeostatic | 9dpa | 4510.330073 | 5065.78829 | 4788.059181 | 0.168181876 |
| homeostatic | 9dpa | 45.28902832 | 34.47762132 | 39.88332482 | -0.393501826 |
| homeostatic | 9dpa | 28.1584618 | 13.04109298 | 20.59977739 | -1.122778978 |
| homeostatic | 9dpa | 39.58372021 | 69.86280905 | 54.72326463 | 0.818873348 |
| homeostatic | 9dpa | 266.4901836 | 348.6149188 | 307.5525512 | 0.38921973 |
| homeostatic | 9dpa | 196.2058381 | 164.1953864 | 180.2006122 | -0.261644813 |
| homeostatic | 9dpa | 86.11884747 | 60.75406296 | 73.43645522 | -0.511183824 |
| homeostatic | 9dpa | 107.7250932 | 89.23936523 | 98.48222922 | -0.259262973 |
| homeostatic | 9dpa | 163.1083427 | 46.51214832 | 104.8102455 | -1.80867955 |
| homeostatic | 9dpa | 316.4965491 | 270.4963379 | 293.4964435 | -0.232696654 |
| homeostatic | 9dpa | 671.0722261 | 543.0526219 | 607.062424 | -0.303477879 |
| homeostatic | 9dpa | 124.3560279 | 167.7620832 | 146.0590555 | 0.431420431 |
| homeostatic | 9dpa | 214.5776191 | 287.3101444 | 250.9438818 | 0.42296266 |
| homeostatic | 9dpa | 209.873471 | 158.7706221 | 184.3220466 | -0.400283746 |
| homeostatic | 9dpa | 734.8111671 | 499.5743474 | 617.1927572 | -0.557176787 |
| homeostatic | 9dpa | 146.7777586 | 99.15239789 | 122.9650783 | -0.558510056 |
| homeostatic | 9dpa | 61.65732642 | 46.29404745 | 53.97568693 | -0.404428871 |
| homeostatic | 9dpa | 68.87428972 | 21.7631357 | 45.31871271 | -1.669264968 |
| homeostatic | 9dpa | 480.543871 | 383.6332977 | 432.0885843 | -0.327423178 |
| homeostatic | 9dpa | 43.76026821 | 65.25647627 | 54.50837224 | 0.578534053 |
| homeostatic | 9dpa | 2504.537824 | 2077.855837 | 2291.196831 | -0.268930806 |
| homeostatic | 9dpa | 151.9271888 | 244.3111493 | 198.1191691 | 0.684803027 |
| homeostatic | 9dpa | 32.8680118 | 22.19276144 | 27.53038662 | -0.57616008 |
| homeostatic | 9dpa | 87.46013331 | 69.83636418 | 78.64824875 | -0.339035169 |
| homeostatic | 9dpa | 5143.187522 | 6072.385905 | 5607.786714 | 0.239518701 |
| homeostatic | 9dpa | 12.08714702 | 38.91192183 | 25.49953442 | 1.689352462 |
| homeostatic | 9dpa | 282.4976913 | 134.3420996 | 208.4198954 | -1.075281653 |
| homeostatic | 9dpa | 866.8326905 | 755.3636365 | 811.0981635 | -0.199128755 |
| homeostatic | 9dpa | 92.10703429 | 43.06604162 | 67.58653796 | -1.09472246 |
| homeostatic | 9dpa | 909.8388431 | 800.0616285 | 854.9502358 | -0.188466526 |
| homeostatic | 9dpa | 274.7421375 | 318.6145306 | 296.678334 | 0.211832471 |
| homeostatic | 9dpa | 65.6637441 | 47.43985433 | 56.55179921 | -0.478399616 |
| homeostatic | 9dpa | 109.367387 | 29.81028996 | 69.5888385 | -1.875805346 |
| homeostatic | 9dpa | 19.23331116 | 32.67595803 | 25.95463459 | 0.755573893 |
| homeostatic | 9dpa | 332.9330257 | 300.8201285 | 316.8765771 | -0.147486295 |
| homeostatic | 9dpa | 34.14573686 | 17.19182662 | 25.66878174 | -0.981938994 |
| homeostatic | 9dpa | 33.41951335 | 55.82031185 | 44.6199126 | 0.740869331 |
| homeostatic | 9dpa | 210.4648345 | 177.9417597 | 194.2032971 | -0.249019235 |
| homeostatic | 9dpa | 19.16708228 | 45.11151536 | 32.13929882 | 1.232161264 |
| homeostatic | 9dpa | 152.1671249 | 108.6743833 | 130.4207541 | -0.488061702 |
| homeostatic | 9dpa | 24.32008477 | 37.39117046 | 30.85562761 | 0.627573022 |
| homeostatic | 9dpa | 166.0521171 | 301.2138707 | 233.6329939 | 0.859846981 |
| homeostatic | 9dpa | 198.8201107 | 271.4223649 | 235.1212378 | 0.447490329 |
| homeostatic | 9dpa | 254.7876331 | 133.2312867 | 194.0094599 | -0.93630113 |

| | | | | | |
|---|---|---|---|---|---|
| homeostatic | 9dpa | 275.1847215 | 339.1805908 | 307.1826562 | 0.299661824 |
| homeostatic | 9dpa | 333.5799866 | 390.4672578 | 362.0236222 | 0.230938198 |
| homeostatic | 9dpa | 208.9525802 | 286.1674897 | 247.560035 | 0.455137304 |
| homeostatic | 9dpa | 99.82681884 | 65.46425572 | 82.64553728 | -0.617504703 |
| homeostatic | 9dpa | 219.1099683 | 265.6857723 | 242.3978703 | 0.278229259 |
| homeostatic | 9dpa | 58.08338763 | 46.42879373 | 52.25609068 | -0.322580142 |
| homeostatic | 9dpa | 65.49430888 | 49.92963808 | 57.71197348 | -0.379963105 |
| homeostatic | 9dpa | 130.7659509 | 75.18553055 | 102.9757407 | -0.793457416 |
| homeostatic | 9dpa | 34.0468158 | 18.32934085 | 26.18807832 | -0.887689308 |
| homeostatic | 9dpa | 233.1268835 | 166.3628099 | 199.7448467 | -0.489897765 |
| homeostatic | 9dpa | 227.7060188 | 117.9199918 | 172.8130053 | -0.944850138 |
| homeostatic | 9dpa | 28.56234646 | 60.61683202 | 44.58958924 | 1.083515371 |
| homeostatic | 9dpa | 955.9410237 | 845.4102157 | 900.6756197 | -0.175662361 |
| homeostatic | 9dpa | 201.44833 | 310.0486239 | 255.7484769 | 0.621258372 |
| homeostatic | 9dpa | 168.5391449 | 111.3773819 | 139.9582634 | -0.600020043 |
| homeostatic | 9dpa | 89.5452602 | 58.58439495 | 74.06482757 | -0.610206289 |
| homeostatic | 9dpa | 17.69739433 | 92.43004265 | 55.06371849 | 2.381433373 |
| homeostatic | 9dpa | 63.33814518 | 42.14128974 | 52.73971746 | -0.576081221 |
| homeostatic | 9dpa | 51.8592394 | 183.9779355 | 117.9185874 | 1.826956174 |
| homeostatic | 9dpa | 140.5168496 | 96.50449233 | 118.5106709 | -0.54673926 |
| homeostatic | 9dpa | 89.30321986 | 60.64852146 | 74.97587066 | -0.553063743 |
| homeostatic | 9dpa | 43.7647859 | 66.91768234 | 55.34123412 | 0.610788668 |
| homeostatic | 9dpa | 245.4346795 | 219.3813896 | 232.4080345 | -0.161111263 |
| homeostatic | 9dpa | 188.0138224 | 156.9000582 | 172.4569403 | -0.264311975 |
| homeostatic | 9dpa | 231.9001084 | 170.653106 | 201.2766072 | -0.443415123 |
| homeostatic | 9dpa | 44.80171702 | 3.172365239 | 23.98704113 | -3.796114457 |
| homeostatic | 9dpa | 31.64521022 | 50.51129446 | 41.07825234 | 0.681594199 |
| homeostatic | 9dpa | 304.6002978 | 364.8605557 | 334.7304268 | 0.264059527 |
| homeostatic | 9dpa | 1491.707265 | 1727.721796 | 1609.714531 | 0.21275494 |
| homeostatic | 9dpa | 103.7446043 | 51.10071754 | 77.4226609 | -1.022742793 |
| homeostatic | 9dpa | 129.6572549 | 24.70045154 | 77.17885323 | -2.386622853 |
| homeostatic | 9dpa | 9.152816733 | 25.96292264 | 17.55786969 | 1.513904399 |
| homeostatic | 9dpa | 414.7552082 | 353.3913549 | 384.0732816 | -0.230674307 |
| homeostatic | 9dpa | 130.9329018 | 97.20244927 | 114.0676755 | -0.436329175 |
| homeostatic | 9dpa | 66.08072535 | 44.43507341 | 55.25789938 | -0.579855849 |
| homeostatic | 9dpa | 227.4951771 | 69.7711842 | 148.6331807 | -1.706170469 |
| homeostatic | 9dpa | 795.5687638 | 889.9484321 | 842.7585979 | 0.160220675 |
| homeostatic | 9dpa | 55.34490105 | 19.22943346 | 37.28716726 | -1.517697039 |
| homeostatic | 9dpa | 32.82123338 | 65.46687616 | 49.14405477 | 0.998859418 |
| homeostatic | 9dpa | 148.438896 | 197.6291367 | 173.0340163 | 0.41605205 |
| homeostatic | 9dpa | 5444.00418 | 4562.11417 | 5003.059175 | -0.254628754 |
| homeostatic | 9dpa | 167.303405 | 95.82045567 | 131.5619303 | -0.802524404 |
| homeostatic | 9dpa | 3124.117369 | 3462.353952 | 3293.235661 | 0.147677668 |
| homeostatic | 9dpa | 475.6365409 | 535.9513926 | 505.7939668 | 0.16895235 |
| homeostatic | 9dpa | 329.4707508 | 302.9844294 | 316.2275901 | -0.126459786 |

| | | | | | |
|---|---|---|---|---|---|
| homeostatic | 9dpa | 404.5026595 | 286.1867205 | 345.34469 | -0.496812743 |
| homeostatic | 9dpa | 214.1895328 | 305.4466254 | 259.8180791 | 0.512071862 |
| homeostatic | 9dpa | 396.3631721 | 291.156534 | 343.759853 | -0.445838551 |
| homeostatic | 9dpa | 1014.92461 | 834.0995549 | 924.5120823 | -0.284754587 |
| homeostatic | 9dpa | 505.762729 | 452.3428995 | 479.0528142 | -0.163016194 |
| homeostatic | 9dpa | 1335.909167 | 1497.161996 | 1416.535582 | 0.165036076 |
| homeostatic | 9dpa | 67.60068314 | 51.24685578 | 59.42376946 | -0.400748478 |
| homeostatic | 9dpa | 413.9757246 | 510.3851722 | 462.1804484 | 0.298910604 |
| homeostatic | 9dpa | 803.2819739 | 670.5875974 | 736.9347856 | -0.259455872 |
| homeostatic | 9dpa | 84.09607942 | 38.15195277 | 61.1240161 | -1.143760542 |
| homeostatic | 9dpa | 627.1068414 | 771.1951795 | 699.1510104 | 0.299569357 |
| homeostatic | 9dpa | 86.3216997 | 52.77580405 | 69.54875187 | -0.720620581 |
| homeostatic | 9dpa | 51.41544164 | 98.695138 | 75.05528982 | 0.935115147 |
| homeostatic | 9dpa | 562.2521781 | 628.2283631 | 595.2402706 | 0.163665795 |
| homeostatic | 9dpa | 138.3507804 | 82.0983215 | 110.224551 | -0.747434791 |
| homeostatic | 9dpa | 29.54750129 | 45.01446326 | 37.28098227 | 0.608714661 |
| homeostatic | 9dpa | 124.7300336 | 107.4603807 | 116.0952072 | -0.211650112 |
| homeostatic | 9dpa | 157.6315377 | 126.123709 | 141.8776234 | -0.328714194 |
| homeostatic | 9dpa | 291.427129 | 246.1266034 | 268.7768662 | -0.245220319 |
| homeostatic | 9dpa | 239.1591675 | 169.3868145 | 204.272991 | -0.50130138 |
| homeostatic | 9dpa | 407.4492465 | 260.8743016 | 334.161774 | -0.643661933 |
| homeostatic | 9dpa | 31.05355035 | 21.55761727 | 26.30558381 | -0.544363665 |
| homeostatic | 9dpa | 815.573574 | 976.309579 | 895.9415765 | 0.258353716 |
| homeostatic | 9dpa | 733.6263563 | 620.9896551 | 677.3080057 | -0.240970194 |
| homeostatic | 9dpa | 79.16676256 | 30.32749271 | 54.74712763 | -1.386535885 |
| homeostatic | 9dpa | 38.28260911 | 26.67397337 | 32.47829124 | -0.540226665 |
| homeostatic | 9dpa | 47.07960804 | 73.83697879 | 60.45829342 | 0.64717678 |
| homeostatic | 9dpa | 168.145429 | 105.0882773 | 136.6168532 | -0.676932954 |
| homeostatic | 9dpa | 474.9382604 | 365.9593877 | 420.4488241 | -0.373651127 |
| homeostatic | 9dpa | 96.38941275 | 16.33756088 | 56.36348682 | -2.566671104 |
| homeostatic | 9dpa | 96.38941275 | 16.33756088 | 56.36348682 | -2.566671104 |
| homeostatic | 9dpa | 96.38941275 | 16.33756088 | 56.36348682 | -2.566671104 |
| homeostatic | 9dpa | 41.78772574 | 23.39875498 | 32.59324036 | -0.821266547 |
| homeostatic | 9dpa | 164.3143174 | 117.9650489 | 141.1396832 | -0.47907609 |
| homeostatic | 9dpa | 63.1129638 | 40.04939463 | 51.58117922 | -0.657576039 |
| homeostatic | 9dpa | 222.4899115 | 173.7512846 | 198.120598 | -0.354906212 |
| homeostatic | 9dpa | 569.0002406 | 413.4606096 | 491.2304251 | -0.459396413 |
| homeostatic | 9dpa | 35.40197253 | 12.17108953 | 23.78653103 | -1.530590646 |
| homeostatic | 9dpa | 11.86238016 | 29.3026654 | 20.58252278 | 1.314500777 |
| homeostatic | 9dpa | 57.37639488 | 33.02212409 | 45.19925948 | -0.808426787 |
| homeostatic | 9dpa | 192.5939239 | 132.8382141 | 162.716069 | -0.534217699 |
| homeostatic | 9dpa | 194.4421243 | 218.3010076 | 206.371566 | 0.164899411 |
| homeostatic | 9dpa | 211.9497702 | 170.3161412 | 191.1329557 | -0.307383629 |
| homeostatic | 9dpa | 70.39461976 | 47.93212549 | 59.16337263 | -0.540247677 |
| homeostatic | 9dpa | 86.03278292 | 117.9660573 | 101.9994201 | 0.459721222 |

| | | | | | |
|---|---|---|---|---|---|
| homeostatic | 9dpa | 108.5990691 | 70.26216822 | 89.43061865 | -0.626625302 |
| homeostatic | 9dpa | 144.190678 | 110.6032583 | 127.3969682 | -0.379318469 |
| homeostatic | 9dpa | 33.39111303 | 71.28508078 | 52.33809691 | 1.09251745 |
| homeostatic | 9dpa | 51.42367578 | 66.84430614 | 59.13399096 | 0.383839362 |
| homeostatic | 9dpa | 40.66584889 | 26.15928852 | 33.41256871 | -0.631590354 |
| homeostatic | 9dpa | 72.35706754 | 90.95678772 | 81.65692763 | 0.338607849 |
| homeostatic | 9dpa | 113.4497638 | 92.46689548 | 102.9583297 | -0.303439031 |
| homeostatic | 9dpa | 71.32219243 | 48.95936103 | 60.14077673 | -0.544585218 |
| homeostatic | 9dpa | 10.87113273 | 36.13952348 | 23.50532811 | 1.726434751 |
| homeostatic | 9dpa | 53.67934137 | 6.520603504 | 30.09997244 | -3.034124784 |
| homeostatic | 9dpa | 56.90450198 | 38.49835888 | 47.70143043 | -0.562406671 |
| homeostatic | 9dpa | 367.9509542 | 446.2523149 | 407.1016345 | 0.279048147 |
| homeostatic | 9dpa | 442.369032 | 355.1096709 | 398.7393514 | -0.312591008 |
| homeostatic | 9dpa | 149.85833 | 122.6440053 | 136.2511677 | -0.283544945 |
| homeostatic | 9dpa | 30.1823682 | 40.33001826 | 35.25619323 | 0.427301801 |
| homeostatic | 9dpa | 417.0404133 | 549.2542118 | 483.1473126 | 0.397661943 |
| homeostatic | 9dpa | 20.93291619 | 34.70432207 | 27.81861913 | 0.730457302 |
| homeostatic | 9dpa | 65.25529536 | 49.82112404 | 57.5382097 | -0.387374899 |
| homeostatic | 9dpa | 1090.685085 | 789.2330228 | 939.9590541 | -0.466124769 |
| homeostatic | 9dpa | 94.81518671 | 73.24640933 | 84.03079802 | -0.378791325 |
| homeostatic | 9dpa | 1001.018011 | 834.2707181 | 917.6443647 | -0.262926525 |
| homeostatic | 9dpa | 106.7250614 | 164.0193745 | 135.372218 | 0.61958675 |
| homeostatic | 9dpa | 14.56174581 | 31.28916092 | 22.92545336 | 1.102388214 |
| homeostatic | 9dpa | 58.80691284 | 46.60993607 | 52.70842446 | -0.330217639 |
| homeostatic | 9dpa | 35.41916812 | 23.73391628 | 29.5765422 | -0.592462666 |
| homeostatic | 9dpa | 394.2213307 | 425.5369634 | 409.879147 | 0.112365203 |
| homeostatic | 9dpa | 99.69362024 | 188.6807352 | 144.1871777 | 0.92124892 |
| homeostatic | 9dpa | 64.0924395 | 203.8367457 | 133.9645926 | 1.668458737 |
| homeostatic | 9dpa | 753.2990418 | 925.9825963 | 839.640819 | 0.297179257 |
| homeostatic | 9dpa | 1698.680303 | 1883.408097 | 1791.0442 | 0.150627559 |
| homeostatic | 9dpa | 28.89247456 | 46.06483887 | 37.47865671 | 0.665325203 |
| homeostatic | 9dpa | 50.91410096 | 32.34811136 | 41.63110616 | -0.655660335 |
| homeostatic | 9dpa | 96.62380572 | 77.96641851 | 87.29511211 | -0.318489598 |
| homeostatic | 9dpa | 273.0876066 | 307.3662232 | 290.2269149 | 0.165527774 |
| homeostatic | 9dpa | 27.66118427 | 47.42780178 | 37.54449303 | 0.782750629 |
| homeostatic | 9dpa | 33.11295467 | 18.02310184 | 25.56802826 | -0.86739141 |
| homeostatic | 9dpa | 42.4111936 | 15.20804069 | 28.80961714 | -1.462541328 |
| homeostatic | 9dpa | 82.38539743 | 61.62684302 | 72.00612022 | -0.428632647 |
| homeostatic | 9dpa | 514.7995899 | 625.40294 | 570.101265 | 0.283218686 |
| homeostatic | 9dpa | 990.4943843 | 1078.213271 | 1034.353827 | 0.121978607 |
| homeostatic | 9dpa | 25.37977727 | 47.73643971 | 36.55810849 | 0.918318453 |
| homeostatic | 9dpa | 259.6070398 | 287.0100733 | 273.3085566 | 0.146339891 |
| homeostatic | 9dpa | 186.8751437 | 52.68688637 | 119.781015 | -1.829227634 |
| homeostatic | 9dpa | 1322.486354 | 1183.222796 | 1252.854575 | -0.160036363 |
| homeostatic | 9dpa | 102.7507955 | 79.90448776 | 91.32764164 | -0.35027055 |

| | | | | | |
|---|---|---|---|---|---|
| homeostatic | 9dpa | 25.95322036 | 46.35419324 | 36.1537068 | 0.839500936 |
| homeostatic | 9dpa | 1891.542908 | 1666.109488 | 1778.826198 | -0.182061545 |
| homeostatic | 9dpa | 1906.823433 | 2042.348269 | 1974.585851 | 0.100722411 |
| homeostatic | 9dpa | 36.76067391 | 60.09340909 | 48.4270415 | 0.714470008 |
| homeostatic | 9dpa | 52.68082803 | 90.09666635 | 71.38874719 | 0.772761239 |
| homeostatic | 9dpa | 54.55029657 | 18.22970806 | 36.39000232 | -1.589151625 |
| homeostatic | 9dpa | 75.81771956 | 41.02489516 | 58.42130736 | -0.873550715 |
| homeostatic | 9dpa | 565.8714156 | 512.8819666 | 539.3766911 | -0.137726144 |
| homeostatic | 9dpa | 151.4814887 | 108.2865439 | 129.8840163 | -0.486338822 |
| homeostatic | 9dpa | 493.9483849 | 352.1194496 | 423.0339172 | -0.48828627 |
| homeostatic | 9dpa | 2010.10088 | 1718.154771 | 1864.127826 | -0.226335267 |
| homeostatic | 9dpa | 58.36783823 | 11.76121118 | 35.06452471 | -2.312991773 |
| homeostatic | 9dpa | 29.553941 | 2.17056569 | 15.86225334 | -3.732384235 |
| homeostatic | 9dpa | 29.10897225 | 52.82308915 | 40.9660307 | 0.865930717 |
| homeostatic | 9dpa | 600.1542698 | 659.0256725 | 629.5899711 | 0.138877966 |
| homeostatic | 9dpa | 121.7729288 | 94.74031544 | 108.2566221 | -0.361122179 |
| homeostatic | 9dpa | 172.2601224 | 128.7177187 | 150.4889205 | -0.413402389 |
| homeostatic | 9dpa | 216.0367698 | 329.9693609 | 273.0030654 | 0.608847192 |
| homeostatic | 9dpa | 70.586301 | 104.2931443 | 87.43972263 | 0.558219662 |
| homeostatic | 9dpa | 49.51713354 | 96.86246069 | 73.18979711 | 0.96315026 |
| homeostatic | 9dpa | 49.40338756 | 72.62641145 | 61.01489951 | 0.558938246 |
| homeostatic | 9dpa | 295.2988877 | 574.1184684 | 434.7086781 | 0.958770278 |
| homeostatic | 9dpa | 3301.8179 | 4027.062845 | 3664.440373 | 0.286822904 |
| homeostatic | 9dpa | 47.61515668 | 23.90952124 | 35.76233896 | -0.978261657 |
| homeostatic | 9dpa | 90.26351202 | 71.15311182 | 80.70831192 | -0.356494004 |
| homeostatic | 9dpa | 111.6594168 | 34.27626489 | 72.96784084 | -1.701420341 |
| homeostatic | 9dpa | 2427.558896 | 2760.778879 | 2594.168887 | 0.186157937 |
| homeostatic | 9dpa | 318.4815659 | 265.2147375 | 291.8481517 | -0.262719427 |
| homeostatic | 9dpa | 109.1194392 | 84.11921576 | 96.61932746 | -0.383489342 |
| homeostatic | 9dpa | 351.9323471 | 261.2789337 | 306.6056404 | -0.431288174 |
| homeostatic | 9dpa | 129.3444471 | 89.69184298 | 109.518145 | -0.532999331 |
| homeostatic | 9dpa | 3698.105308 | 3448.454402 | 3573.279855 | -0.101478222 |
| homeostatic | 9dpa | 198.9120648 | 154.1650154 | 176.5385401 | -0.366139307 |
| homeostatic | 9dpa | 48.2939706 | 36.39242253 | 42.34319656 | -0.428867669 |
| homeostatic | 9dpa | 196.3803165 | 158.610235 | 177.4952757 | -0.312045458 |
| homeostatic | 9dpa | 42.724139 | 146.3932991 | 94.55871907 | 1.776232535 |
| homeostatic | 9dpa | 567.1427951 | 789.2566707 | 678.1997329 | 0.477420171 |
| homeostatic | 9dpa | 125.9868148 | 65.43968995 | 95.71325235 | -0.950405346 |
| homeostatic | 9dpa | 21.91218413 | 62.57751883 | 42.24485148 | 1.511074103 |
| homeostatic | 9dpa | 229.5178262 | 117.3884243 | 173.4531252 | -0.966544084 |
| homeostatic | 9dpa | 132.001176 | 157.8575891 | 144.9293826 | 0.260795994 |
| homeostatic | 9dpa | 48.8361006 | 10.43926605 | 29.63768332 | -2.220689213 |
| homeostatic | 9dpa | 494.8754149 | 301.9827256 | 398.4290702 | -0.713326252 |
| homeostatic | 9dpa | 82.66625675 | 134.1301668 | 108.3982118 | 0.695875816 |
| homeostatic | 9dpa | 127.8208793 | 24.76414854 | 76.29251393 | -2.372086066 |

| | | | | | |
|---|---|---|---|---|---|
| homeostatic | 9dpa | 56.62761737 | 4.34113138 | 30.48437438 | -3.687099899 |
| homeostatic | 9dpa | 17.14886225 | 137.968176 | 77.55851911 | 3.007999363 |
| homeostatic | 9dpa | 556.1115319 | 722.7946338 | 639.4530828 | 0.37957146 |
| homeostatic | 9dpa | 54.20922967 | 66.3687821 | 60.28900589 | 0.286769422 |
| homeostatic | 9dpa | 126.5521823 | 61.70794931 | 94.1300658 | -1.041967341 |
| homeostatic | 9dpa | 217.6429281 | 254.0436126 | 235.8432703 | 0.220005725 |
| homeostatic | 9dpa | 159.217796 | 109.0752426 | 134.1465193 | -0.54964331 |
| homeostatic | 9dpa | 9.864847447 | 44.36408807 | 27.11446776 | 2.171100521 |
| homeostatic | 9dpa | 19.41195733 | 57.05653953 | 38.23424843 | 1.554963757 |
| homeostatic | 9dpa | 4529.136663 | 3485.93779 | 4007.537227 | -0.377377332 |
| homeostatic | 9dpa | 23.18790794 | 7.844938505 | 15.51642322 | -1.560685069 |
| homeostatic | 9dpa | 87.70154007 | 64.56737499 | 76.13445753 | -0.451714021 |
| homeostatic | 9dpa | 163.9697868 | 189.2424986 | 176.6061427 | 0.195457169 |
| homeostatic | 9dpa | 158.3407346 | 132.8735051 | 145.6071198 | -0.262660747 |
| homeostatic | 9dpa | 1984.470006 | 1820.55346 | 1902.511733 | -0.12467576 |
| homeostatic | 9dpa | 17.42814909 | 85.10738657 | 51.26776783 | 2.284412528 |
| homeostatic | 9dpa | 114.1118343 | 71.5764667 | 92.84415052 | -0.672151663 |
| homeostatic | 9dpa | 64.04698971 | 90.19522388 | 77.1211068 | 0.497656489 |
| homeostatic | 9dpa | 78.36532881 | 119.4860017 | 98.92566527 | 0.606887957 |
| homeostatic | 9dpa | 57.88406121 | 71.53017559 | 64.7071184 | 0.312625758 |
| homeostatic | 9dpa | 105.4934648 | 62.86570192 | 84.17958334 | -0.743557893 |
| homeostatic | 9dpa | 77.04749092 | 41.50568811 | 59.27658952 | -0.88438019 |
| homeostatic | 9dpa | 160.7205981 | 127.6966684 | 144.2086332 | -0.330798997 |
| homeostatic | 9dpa | 154.4321347 | 191.3657317 | 172.8989332 | 0.306488481 |
| homeostatic | 9dpa | 526.8326013 | 600.3227598 | 563.5776806 | 0.187237796 |
| homeostatic | 9dpa | 105.8609211 | 86.70266257 | 96.28179182 | -0.283669278 |
| homeostatic | 9dpa | 105.8609211 | 86.70266257 | 96.28179182 | -0.283669278 |
| homeostatic | 9dpa | 310.0503764 | 266.359241 | 288.2048087 | -0.221428379 |
| homeostatic | 9dpa | 4.040786959 | 21.31130182 | 12.67604439 | 2.398386567 |
| homeostatic | 9dpa | 117.939568 | 71.92614301 | 94.93285551 | -0.712926414 |
| homeostatic | 9dpa | 2055.291453 | 2300.092411 | 2177.691932 | 0.162423491 |
| homeostatic | 9dpa | 22.06423466 | 36.67236999 | 29.36830232 | 0.746289329 |
| homeostatic | 9dpa | 274.9225491 | 213.0615187 | 243.9920339 | -0.369343246 |
| homeostatic | 9dpa | 1573.174242 | 2578.910898 | 2076.04257 | 0.713164883 |
| homeostatic | 9dpa | 94.84689265 | 60.9775231 | 77.91220788 | -0.643096315 |
| homeostatic | 9dpa | 15106.73315 | 18131.49014 | 16619.11165 | 0.263328916 |
| homeostatic | 9dpa | 97.86315852 | 137.1588684 | 117.5110135 | 0.488826118 |
| homeostatic | 9dpa | 83.27256969 | 63.77913797 | 73.52585383 | -0.381178454 |
| homeostatic | 9dpa | 157.8928905 | 121.6786502 | 139.7857704 | -0.384674924 |
| homeostatic | 9dpa | 50.5208833 | 73.00739168 | 61.76413749 | 0.527648938 |
| homeostatic | 9dpa | 101.0229793 | 85.01599846 | 93.01948887 | -0.252261567 |
| homeostatic | 9dpa | 123.9556143 | 191.4116115 | 157.6836129 | 0.625860065 |
| homeostatic | 9dpa | 118.1560246 | 141.0251977 | 129.5906112 | 0.260526154 |
| homeostatic | 9dpa | 5.862978547 | 41.26733093 | 23.56515474 | 2.804364151 |
| homeostatic | 9dpa | 209.7601772 | 241.5418621 | 225.6510197 | 0.208183104 |

| | | | | | |
| --- | --- | --- | --- | --- | --- |
| homeostatic | 9dpa | 38.2876118 | 19.58703262 | 28.93732221 | -0.964427808 |
| homeostatic | 9dpa | 136.1578406 | 115.1867605 | 125.6723006 | -0.241451428 |
| homeostatic | 9dpa | 100.9753274 | 51.49817067 | 76.23674901 | -0.966446595 |
| homeostatic | 9dpa | 67.54038007 | 212.0624183 | 139.8013992 | 1.651597594 |
| homeostatic | 9dpa | 79.87218613 | 99.9632301 | 89.91770811 | 0.327005957 |
| homeostatic | 9dpa | 58.48615912 | 28.91593107 | 43.70104509 | -1.014012844 |
| homeostatic | 9dpa | 38.70312424 | 21.46584825 | 30.08448625 | -0.836444883 |
| homeostatic | 9dpa | 80.91751986 | 48.09336924 | 64.50544455 | -0.744384309 |
| homeostatic | 9dpa | 101.1846863 | 71.7792593 | 86.4819728 | -0.490056163 |
| homeostatic | 9dpa | 950.7486108 | 801.6214036 | 876.1850072 | -0.244491356 |
| homeostatic | 9dpa | 1610.060599 | 1006.272089 | 1308.166344 | -0.678222518 |
| homeostatic | 9dpa | 220.1180997 | 126.7933499 | 173.4557248 | -0.80031035 |
| homeostatic | 9dpa | 285.0710471 | 74.61169246 | 179.8413698 | -1.934699387 |
| homeostatic | 9dpa | 232.2866579 | 202.93399 | 217.610324 | -0.196971032 |
| homeostatic | 9dpa | 3040.047317 | 3415.631193 | 3227.839255 | 0.167918706 |
| homeostatic | 9dpa | 388.0704581 | 320.6040817 | 354.3372699 | -0.273461146 |
| homeostatic | 9dpa | 105.2327445 | 137.3734521 | 121.3030983 | 0.377104406 |
| homeostatic | 9dpa | 186.8674547 | 165.1815298 | 176.0244923 | -0.174133111 |
| homeostatic | 9dpa | 23.22641501 | 264.5741271 | 143.9002711 | 3.508034825 |
| homeostatic | 9dpa | 48.90841878 | 12.67825987 | 30.79333932 | -1.960159881 |
| homeostatic | 9dpa | 284.6517389 | 234.2094108 | 259.4305749 | -0.284956874 |
| homeostatic | 9dpa | 126.1291724 | 184.0720158 | 155.1005941 | 0.545884002 |
| homeostatic | 9dpa | 94.92603192 | 74.96724499 | 84.94663846 | -0.344704362 |
| homeostatic | 9dpa | 319.8925649 | 529.8292255 | 424.8608952 | 0.728374427 |
| homeostatic | 9dpa | 398.7415158 | 491.7383301 | 445.2399229 | 0.303568418 |
| homeostatic | 9dpa | 111.9800901 | 129.6503912 | 120.8152406 | 0.215915936 |
| homeostatic | 9dpa | 126.2107683 | 143.713506 | 134.9621371 | 0.188614688 |
| homeostatic | 9dpa | 29.51202391 | 56.65683662 | 43.08443027 | 0.940575572 |
| homeostatic | 9dpa | 178.8008403 | 224.1086543 | 201.4547473 | 0.32490117 |
| homeostatic | 9dpa | 184.9418159 | 98.78517674 | 141.8634963 | -0.904243583 |
| homeostatic | 9dpa | 59.92062844 | 72.89517776 | 66.4079031 | 0.278847101 |
| homeostatic | 9dpa | 51.62917362 | 27.46907362 | 39.54912362 | -0.921259256 |
| homeostatic | 9dpa | 9.613756109 | 74.07649281 | 41.84512446 | 2.945259107 |
| homeostatic | 9dpa | 148.3306005 | 127.7678222 | 138.0492113 | -0.221589816 |
| homeostatic | 9dpa | 136.1194669 | 193.6335748 | 164.8765209 | 0.503811685 |
| homeostatic | 9dpa | 9.994588308 | 89.68743711 | 49.84101271 | 3.167493642 |
| homeostatic | 9dpa | 313.3253641 | 253.129902 | 283.227633 | -0.306811339 |
| homeostatic | 9dpa | 384.0525551 | 309.5881093 | 346.8203322 | -0.313587053 |
| homeostatic | 9dpa | 412.756611 | 461.7106253 | 437.2336181 | 0.161966795 |
| homeostatic | 9dpa | 833.4216051 | 712.9459668 | 773.1837859 | -0.22431252 |
| homeostatic | 9dpa | 398.0936129 | 322.460373 | 360.276993 | -0.306288795 |
| homeostatic | 9dpa | 69.43363208 | 94.04524024 | 81.73943616 | 0.440461374 |
| homeostatic | 9dpa | 21.80001176 | 111.239028 | 66.51951986 | 2.352743039 |
| homeostatic | 9dpa | 104.457619 | 132.4091721 | 118.4333955 | 0.347472829 |
| homeostatic | 9dpa | 274.5721801 | 248.3365634 | 261.4543717 | -0.149659218 |

| | | | | | |
|---|---|---|---|---|---|
| homeostatic | 9dpa | 17091.56879 | 19548.30329 | 18319.93604 | 0.193908182 |
| homeostatic | 9dpa | 27.47731812 | 45.63089151 | 36.55410482 | 0.735863319 |
| homeostatic | 9dpa | 115.0825915 | 14.35912687 | 64.7208592 | -2.994164475 |
| homeostatic | 9dpa | 65.04122657 | 27.01731487 | 46.02927072 | -1.275171171 |
| homeostatic | 9dpa | 100.7751972 | 30.06639041 | 65.42079379 | -1.745014123 |
| homeostatic | 9dpa | 801.1998472 | 994.9753549 | 898.0876011 | 0.313353733 |
| homeostatic | 9dpa | 132.2819119 | 84.63259493 | 108.4572534 | -0.642718089 |
| homeostatic | 9dpa | 6.670811962 | 32.32906303 | 19.4999375 | 2.280998205 |
| homeostatic | 9dpa | 63.12261989 | 44.51064442 | 53.81663215 | -0.517103374 |
| homeostatic | 9dpa | 33.14062556 | 19.50733056 | 26.32397806 | -0.766982599 |
| homeostatic | 9dpa | 31.63997358 | 43.94573729 | 37.79285543 | 0.466824866 |
| homeostatic | 9dpa | 206.4545562 | 173.0953141 | 189.7749351 | -0.256938557 |
| homeostatic | 9dpa | 31.8273802 | 63.5710258 | 47.699203 | 1.001839993 |
| homeostatic | 9dpa | 77.73696377 | 60.0712523 | 68.90410803 | -0.379462297 |
| homeostatic | 9dpa | 123.7141969 | 94.07689725 | 108.8955471 | -0.387121539 |
| homeostatic | 9dpa | 37.74891949 | 63.65570753 | 50.70231351 | 0.753015167 |
| homeostatic | 9dpa | 188.8241417 | 258.03961 | 223.4318758 | 0.448978572 |
| homeostatic | 9dpa | 354.2836022 | 397.9246573 | 376.1041297 | 0.17080429 |
| homeostatic | 9dpa | 121.7431335 | 143.7593876 | 132.7512605 | 0.246451535 |
| homeostatic | 9dpa | 52.41689602 | 88.72165084 | 70.56927343 | 0.753561244 |
| homeostatic | 9dpa | 136.4286285 | 32.21760875 | 84.32311861 | -2.0858021 |
| homeostatic | 9dpa | 236.8607333 | 283.281899 | 260.0713162 | 0.260826354 |
| homeostatic | 9dpa | 160.1766008 | 94.7612068 | 127.4689038 | -0.761499293 |
| homeostatic | 9dpa | 155.0401042 | 135.9737376 | 145.5069209 | -0.192307036 |
| homeostatic | 9dpa | 261.7792529 | 368.186633 | 314.982943 | 0.491722022 |
| homeostatic | 9dpa | 1106.336077 | 1234.403447 | 1170.369762 | 0.157203614 |
| homeostatic | 9dpa | 37.03299548 | 56.13841864 | 46.58570706 | 0.61149196 |
| homeostatic | 9dpa | 275.3638348 | 209.1067626 | 242.2352987 | -0.394325685 |
| homeostatic | 9dpa | 55.41773472 | 24.13546322 | 39.77659897 | -1.197738087 |
| homeostatic | 9dpa | 150.1776023 | 205.7256512 | 177.9516268 | 0.456565581 |
| homeostatic | 9dpa | 100.6689793 | 51.58505634 | 76.1270178 | -0.96236696 |
| homeostatic | 9dpa | 36.87022404 | 189.4781408 | 113.1741824 | 2.362206072 |
| homeostatic | 9dpa | 40.85449232 | 100.7476296 | 70.80106096 | 1.302261141 |
| homeostatic | 9dpa | 45.90148925 | 79.63703741 | 62.76926333 | 0.787433573 |
| homeostatic | 9dpa | 98.64004698 | 118.5147621 | 108.5774045 | 0.26664668 |
| homeostatic | 9dpa | 715.6391734 | 777.8383075 | 746.7387405 | 0.119944731 |
| homeostatic | 9dpa | 43.9525944 | 96.52885808 | 70.24072624 | 1.13985153 |
| homeostatic | 9dpa | 1029.729972 | 747.1712521 | 888.4506118 | -0.462906688 |
| homeostatic | 9dpa | 18.51074216 | 35.81009833 | 27.16042025 | 0.945516119 |
| homeostatic | 9dpa | 27.45535557 | 5.919050639 | 16.68720311 | -2.224052862 |
| homeostatic | 9dpa | 117.7655965 | 143.917071 | 130.8413338 | 0.281676579 |
| homeostatic | 9dpa | 3645.27661 | 4132.481865 | 3888.879237 | 0.181493495 |
| homeostatic | 9dpa | 347.1062983 | 314.6101472 | 330.8582227 | -0.138377529 |
| homeostatic | 9dpa | 159.9058605 | 239.770783 | 199.8383217 | 0.58429858 |
| homeostatic | 9dpa | 370.6060426 | 426.9506938 | 398.7783682 | 0.200702106 |

| | | | | | |
|---|---|---|---|---|---|
| homeostatic | 9dpa | 44.29130109 | 67.78019688 | 56.03574899 | 0.612783294 |
| homeostatic | 9dpa | 41.16130897 | 14.07843324 | 27.6198711 | -1.552821761 |
| homeostatic | 9dpa | 284.30428 | 365.3960934 | 324.8501867 | 0.359233028 |
| homeostatic | 9dpa | 76.86277254 | 101.7944793 | 89.3286259 | 0.398793625 |
| homeostatic | 9dpa | 866.0362573 | 931.6061654 | 898.8212113 | 0.107856827 |
| homeostatic | 9dpa | 135.4006281 | 101.9020732 | 118.6513507 | -0.411129118 |
| homeostatic | 9dpa | 162.4839578 | 136.3478589 | 149.4159083 | -0.255919562 |
| homeostatic | 9dpa | 292.930529 | 323.6267075 | 308.2786182 | 0.14331623 |
| homeostatic | 9dpa | 158.0026954 | 115.3521195 | 136.6774075 | -0.462634862 |
| homeostatic | 9dpa | 86.30168918 | 56.83300866 | 71.56734892 | -0.597740782 |
| homeostatic | 9dpa | 58.69802932 | 34.80861874 | 46.75332403 | -0.746877893 |
| homeostatic | 9dpa | 63.75636492 | 88.35320095 | 76.05478294 | 0.472716174 |
| homeostatic | 9dpa | 557.4852941 | 503.1396525 | 530.3124733 | -0.146079114 |
| homeostatic | 9dpa | 19.4787395 | 68.46342587 | 43.97108268 | 1.814839351 |
| homeostatic | 9dpa | 128.4133974 | 94.02365518 | 111.2185263 | -0.44476396 |
| homeostatic | 9dpa | 574.1315687 | 706.1312559 | 640.1314123 | 0.298476184 |
| homeostatic | 9dpa | 34.59516402 | 65.78760089 | 50.19138246 | 0.925906375 |
| homeostatic | 9dpa | 277.8349146 | 162.9627093 | 220.3988119 | -0.770000899 |
| homeostatic | 9dpa | 59.72118363 | 41.52202827 | 50.62160595 | -0.53579907 |
| homeostatic | 9dpa | 219.4250101 | 154.3792025 | 186.9021063 | -0.504888632 |
| homeostatic | 9dpa | 211.6466385 | 241.3213689 | 226.4840037 | 0.180521321 |
| homeostatic | 9dpa | 61.32096173 | 4.488587529 | 32.90477463 | -3.770853581 |
| homeostatic | 9dpa | 5706.875031 | 3774.394847 | 4740.634939 | -0.596485617 |
| homeostatic | 9dpa | 480.9807442 | 942.4442677 | 711.712506 | 0.970400148 |
| homeostatic | 9dpa | 11.77300621 | 35.32031081 | 23.54665851 | 1.585434698 |
| homeostatic | 9dpa | 5238.425013 | 4535.524893 | 4886.974953 | -0.208234029 |
| homeostatic | 9dpa | 96.43761175 | 71.06278127 | 83.75019651 | -0.443258138 |
| homeostatic | 9dpa | 404.0870834 | 364.0033685 | 384.045226 | -0.157825645 |
| homeostatic | 9dpa | 275.6830766 | 100.9247937 | 188.3039351 | -1.451396771 |
| homeostatic | 9dpa | 43.2522186 | 63.65434403 | 53.45328132 | 0.562657879 |
| homeostatic | 9dpa | 217.7081472 | 173.219025 | 195.4635861 | -0.33251384 |
| homeostatic | 9dpa | 84.59283158 | 40.96299267 | 62.77791212 | -1.050666334 |
| homeostatic | 9dpa | 149.1634338 | 97.07906624 | 123.12125 | -0.618373699 |
| homeostatic | 9dpa | 408.2072577 | 194.437899 | 301.3225783 | -1.071638034 |
| homeostatic | 9dpa | 372.8195365 | 215.6442189 | 294.2318777 | -0.789807527 |
| homeostatic | 9dpa | 63.7327215 | 17.48292147 | 40.60782148 | -1.864700988 |
| homeostatic | 9dpa | 73.90143739 | 99.34050821 | 86.6209728 | 0.426568978 |
| homeostatic | 9dpa | 171.7514276 | 252.6965221 | 212.2239749 | 0.558073589 |
| homeostatic | 9dpa | 39.18283039 | 14.0816403 | 26.63223534 | -1.473751236 |
| homeostatic | 9dpa | 752.1639691 | 1477.501108 | 1114.832539 | 0.974089228 |
| homeostatic | 9dpa | 141.0696254 | 173.8781605 | 157.473893 | 0.29968669 |
| homeostatic | 9dpa | 52.17781267 | 67.82945375 | 60.00363321 | 0.384078592 |
| homeostatic | 9dpa | 67.75105956 | 18.60316431 | 43.17711194 | -1.859230985 |
| homeostatic | 9dpa | 93.48029489 | 64.12507362 | 78.80268425 | -0.547324447 |
| homeostatic | 9dpa | 25.9643625 | 36.82984172 | 31.39710211 | 0.496377781 |

| | | | | | |
|---|---|---|---|---|---|
| homeostatic | 9dpa | 110.7715144 | 64.67001537 | 87.7207649 | -0.777504968 |
| homeostatic | 9dpa | 37.35878026 | 19.2182226 | 28.28850143 | -0.955510651 |
| homeostatic | 9dpa | 69.16996971 | 202.1959223 | 135.682946 | 1.546997842 |
| homeostatic | 9dpa | 317.8960209 | 270.4961336 | 294.1960772 | -0.229416692 |
| homeostatic | 9dpa | 56.77525094 | 20.34544131 | 38.56034612 | -1.488748159 |
| homeostatic | 9dpa | 1046.441957 | 1146.410832 | 1096.426395 | 0.130741322 |
| homeostatic | 9dpa | 381.0314886 | 412.1370864 | 396.5842875 | 0.112746295 |
| homeostatic | 9dpa | 2386.412747 | 879.2593096 | 1632.836028 | -1.440286619 |
| homeostatic | 9dpa | 44.4111635 | 26.16622548 | 35.28869449 | -0.756971911 |
| homeostatic | 9dpa | 1166.220986 | 1608.449209 | 1387.335097 | 0.463274979 |
| homeostatic | 9dpa | 289.5061348 | 332.2273044 | 310.8667196 | 0.199274273 |
| homeostatic | 9dpa | 303.1840094 | 498.8817935 | 401.0329014 | 0.718069183 |
| homeostatic | 9dpa | 108.2186011 | 81.27221787 | 94.74540947 | -0.406356184 |
| homeostatic | 9dpa | 55.28043769 | 37.98752544 | 46.63398156 | -0.543909299 |
| homeostatic | 9dpa | 28.98312227 | 16.04167836 | 22.51240031 | -0.847608064 |
| homeostatic | 9dpa | 604.3890257 | 672.7035438 | 638.5462847 | 0.158984484 |
| homeostatic | 9dpa | 1663.707594 | 1461.677769 | 1562.692681 | -0.187450822 |
| homeostatic | 9dpa | 162.1400118 | 196.4994185 | 179.3197151 | 0.278457359 |
| homeostatic | 9dpa | 63.84571398 | 101.1327222 | 82.48921808 | 0.659046887 |
| homeostatic | 9dpa | 278.9322193 | 304.7344825 | 291.8333509 | 0.135320157 |
| homeostatic | 9dpa | 314.7944975 | 252.9643351 | 283.8794163 | -0.317329381 |
| homeostatic | 9dpa | 41.93250817 | 5.906036222 | 23.9192722 | -2.826416257 |
| homeostatic | 9dpa | 31.50213687 | 17.93226728 | 24.71720207 | -0.797187176 |
| homeostatic | 9dpa | 406.6978796 | 475.1967328 | 440.9473062 | 0.221994562 |
| homeostatic | 9dpa | 342.0196444 | 420.7016105 | 381.3606275 | 0.303127765 |
| homeostatic | 9dpa | 120.8619707 | 98.51226548 | 109.6871181 | -0.284767769 |
| homeostatic | 9dpa | 184.9656041 | 345.3283948 | 265.1469995 | 0.90192371 |
| homeostatic | 9dpa | 295.7185682 | 388.7211878 | 342.219878 | 0.393491247 |
| homeostatic | 9dpa | 57.67784489 | 75.33197222 | 66.50490856 | 0.379924975 |
| homeostatic | 9dpa | 681.9791489 | 775.4730852 | 728.726117 | 0.183970379 |
| homeostatic | 9dpa | 768.4555845 | 881.9862757 | 825.2209301 | 0.201305634 |
| homeostatic | 9dpa | 283.8127842 | 184.833443 | 234.3231136 | -0.621110344 |
| homeostatic | 9dpa | 99.31958645 | 114.7207127 | 107.0201496 | 0.217915495 |
| homeostatic | 9dpa | 54.23287021 | 145.5260518 | 99.87946102 | 1.425115738 |
| homeostatic | 9dpa | 78.68033788 | 41.18411525 | 59.93222656 | -0.937451981 |
| homeostatic | 9dpa | 356.2268233 | 245.4805819 | 300.8537026 | -0.538986041 |
| homeostatic | 9dpa | 28.52184013 | 13.62467712 | 21.07325863 | -1.076158305 |
| homeostatic | 9dpa | 69.08578602 | 48.92810912 | 59.00694757 | -0.499511472 |
| homeostatic | 9dpa | 102.1130944 | 121.2152552 | 111.6641748 | 0.247399574 |
| homeostatic | 9dpa | 38.9317748 | 3.045708205 | 20.9887415 | -3.681098881 |
| homeostatic | 9dpa | 310.7462132 | 233.3399196 | 272.0430664 | -0.415281373 |
| homeostatic | 9dpa | 39.26825659 | 54.32756714 | 46.79791187 | 0.469439042 |
| homeostatic | 9dpa | 1462.193812 | 1206.996548 | 1334.59518 | -0.276058804 |
| homeostatic | 9dpa | 33.83267348 | 10.05589353 | 21.94428351 | -1.763695947 |
| homeostatic | 9dpa | 802.8311952 | 735.8207126 | 769.3259539 | -0.12436424 |

| | | | | | |
|---|---|---|---|---|---|
| homeostatic | 9dpa | 38.40615953 | 61.49720668 | 49.9516831 | 0.669902515 |
| homeostatic | 9dpa | 110.2692594 | 137.1216407 | 123.69545 | 0.316094326 |
| homeostatic | 9dpa | 113.6260367 | 71.26694667 | 92.4464917 | -0.678154985 |
| homeostatic | 9dpa | 54.3676797 | 108.9139416 | 81.64081064 | 1.000009684 |
| homeostatic | 9dpa | 542.5245334 | 406.8273166 | 474.675925 | -0.414054998 |
| homeostatic | 9dpa | 38.09853573 | 123.1142682 | 80.60640195 | 1.691225706 |
| homeostatic | 9dpa | 165.2034612 | 100.4322931 | 132.8178771 | -0.722464264 |
| homeostatic | 9dpa | 372.3250953 | 249.842254 | 311.0836747 | -0.57857063 |
| homeostatic | 9dpa | 942.0705709 | 1040.456389 | 991.2634798 | 0.144267757 |
| homeostatic | 9dpa | 35.49576768 | 24.69180624 | 30.09378696 | -0.523402929 |
| homeostatic | 9dpa | 451.4042165 | 488.5216228 | 469.9629196 | 0.115544059 |
| homeostatic | 9dpa | 27.94458977 | 57.97980671 | 42.96219824 | 1.053246881 |
| homeostatic | 9dpa | 174.2872358 | 136.8906758 | 155.5889558 | -0.342863167 |
| homeostatic | 9dpa | 249.8986062 | 428.7625942 | 339.3306002 | 0.778999897 |
| homeostatic | 9dpa | 249.8986062 | 428.7625942 | 339.3306002 | 0.778999897 |
| homeostatic | 9dpa | 25.52978015 | 8.377671858 | 16.95372601 | -1.625802905 |
| homeostatic | 9dpa | 3490.91285 | 4511.492334 | 4001.202592 | 0.370135612 |
| homeostatic | 9dpa | 56.85960883 | 26.01225054 | 41.43592968 | -1.119444226 |
| homeostatic | 9dpa | 84.65005557 | 102.0149787 | 93.33251716 | 0.274459334 |
| homeostatic | 9dpa | 91.58452184 | 74.81315208 | 83.19883696 | -0.302896615 |
| homeostatic | 9dpa | 158.8366691 | 195.0058613 | 176.9212652 | 0.297122249 |
| homeostatic | 9dpa | 77.11794144 | 51.65502901 | 64.38648522 | -0.564658984 |
| homeostatic | 9dpa | 571.6850392 | 483.5345257 | 527.6097825 | -0.239744416 |
| homeostatic | 9dpa | 170.969691 | 136.3913646 | 153.6805278 | -0.334519598 |
| homeostatic | 9dpa | 39.87100233 | 61.0052194 | 50.43811086 | 0.610641984 |
| homeostatic | 9dpa | 68.17046689 | 51.1160551 | 59.643261 | -0.428683625 |
| homeostatic | 9dpa | 903.9286316 | 1265.408363 | 1084.668497 | 0.48529385 |
| homeostatic | 9dpa | 48.43815834 | 14.96815054 | 31.70315444 | -1.698207628 |
| homeostatic | 9dpa | 4437.353948 | 2554.120285 | 3495.737117 | -0.796917206 |
| homeostatic | 9dpa | 95.25186622 | 127.4392013 | 111.3455338 | 0.424268804 |
| homeostatic | 9dpa | 51.60070784 | 27.86495513 | 39.73283149 | -0.870857684 |
| homeostatic | 9dpa | 237.213354 | 285.9056045 | 261.5594792 | 0.272016463 |
| homeostatic | 9dpa | 2047.320555 | 1610.923174 | 1829.121864 | -0.34605863 |
| homeostatic | 9dpa | 82.71601859 | 43.96778516 | 63.34190188 | -0.902691662 |
| homeostatic | 9dpa | 124.656583 | 88.76961988 | 106.7131015 | -0.489972234 |
| homeostatic | 9dpa | 91.37295195 | 110.5098654 | 100.9414087 | 0.281318686 |
| homeostatic | 9dpa | 16.94705272 | 39.26350054 | 28.10527663 | 1.209240874 |
| homeostatic | 9dpa | 435.5948983 | 495.9154339 | 465.7551661 | 0.191628451 |
| homeostatic | 9dpa | 346.3614659 | 206.659997 | 276.5107315 | -0.741607471 |
| homeostatic | 9dpa | 116.8163018 | 100.7651305 | 108.7907162 | -0.222625412 |
| homeostatic | 9dpa | 4199.346743 | 3833.022417 | 4016.18458 | -0.130970332 |
| homeostatic | 9dpa | 3.607986798 | 44.68266999 | 24.1453284 | 3.619921848 |
| homeostatic | 9dpa | 42.7223216 | 127.7297706 | 85.22604608 | 1.577620083 |
| homeostatic | 9dpa | 90.31704288 | 124.7856829 | 107.5513629 | 0.468916208 |
| homeostatic | 9dpa | 64.07669753 | 117.4582793 | 90.76748844 | 0.876402391 |

| | | | | | |
|---|---|---|---|---|---|
| homeostatic | 9dpa | 2099.693403 | 2369.810056 | 2234.75173 | 0.174741095 |
| homeostatic | 9dpa | 178.1458827 | 91.18923315 | 134.6675579 | -0.970314508 |
| homeostatic | 9dpa | 95.43878785 | 79.4227557 | 87.43077177 | -0.268639838 |
| homeostatic | 9dpa | 124.4456971 | 163.7940488 | 144.1198729 | 0.399427818 |
| homeostatic | 9dpa | 34.23180865 | 53.23780343 | 43.73480604 | 0.629646732 |
| homeostatic | 9dpa | 304.9962923 | 244.2217453 | 274.6090188 | -0.320874202 |
| homeostatic | 9dpa | 367.0541612 | 266.3985839 | 316.7263725 | -0.462035775 |
| homeostatic | 9dpa | 346.9580727 | 253.0953031 | 300.0266879 | -0.458809773 |
| homeostatic | 9dpa | 172.7720182 | 303.857622 | 238.3148201 | 0.812369482 |
| homeostatic | 9dpa | 108.1582343 | 23.19068288 | 65.67445858 | -2.217555233 |
| homeostatic | 9dpa | 128.2652468 | 150.4394136 | 139.3523302 | 0.223869951 |
| homeostatic | 9dpa | 58.29522927 | 36.15283368 | 47.22403148 | -0.688016268 |
| homeostatic | 9dpa | 196.7282366 | 171.5690337 | 184.1486352 | -0.189886983 |
| homeostatic | 9dpa | 80.8082472 | 40.94306123 | 60.87565421 | -0.977118229 |
| homeostatic | 9dpa | 24.50072365 | 4.697149217 | 14.59893643 | -2.394133619 |
| homeostatic | 9dpa | 41.80790417 | 64.30404575 | 53.05597496 | 0.616641096 |
| homeostatic | 9dpa | 34.21755086 | 68.35764907 | 51.28759997 | 0.99878061 |
| homeostatic | 9dpa | 10.53870442 | 76.69152806 | 43.61511624 | 2.866444564 |
| homeostatic | 9dpa | 109.156913 | 125.5704174 | 117.3636652 | 0.20543739 |
| homeostatic | 9dpa | 199.9391561 | 299.7604628 | 249.8498094 | 0.585469381 |
| homeostatic | 9dpa | 455.2813198 | 370.8284116 | 413.0548657 | -0.293114931 |
| homeostatic | 9dpa | 34.21537357 | 85.16895681 | 59.69216519 | 1.313337834 |
| homeostatic | 9dpa | 28.06717962 | 52.02478309 | 40.04598136 | 0.890532273 |
| homeostatic | 9dpa | 36.08865446 | 52.098941 | 44.09379773 | 0.530188873 |
| homeostatic | 9dpa | 43.79508286 | 77.76109682 | 60.77808984 | 0.827547623 |
| homeostatic | 9dpa | 14802.69374 | 16309.7696 | 15556.23167 | 0.139796899 |
| homeostatic | 9dpa | 67.40468054 | 37.86517625 | 52.6349284 | -0.827515925 |
| homeostatic | 9dpa | 529.6487089 | 573.9012496 | 551.7749793 | 0.121346995 |
| homeostatic | 9dpa | 172.7428462 | 118.5342133 | 145.6385297 | -0.542739305 |
| homeostatic | 9dpa | 70.45904833 | 89.33705838 | 79.89805335 | 0.342165987 |
| homeostatic | 9dpa | 57.34368085 | 7.360461496 | 32.35207117 | -2.964936018 |
| homeostatic | 9dpa | 115.006075 | 384.252161 | 249.629118 | 1.740226681 |
| homeostatic | 9dpa | 52.64041956 | 93.45938067 | 73.04990012 | 0.825189604 |
| homeostatic | 9dpa | 1005.333842 | 845.3898021 | 925.361822 | -0.251559732 |
| homeostatic | 9dpa | 282.4870607 | 443.7296438 | 363.1083523 | 0.652215478 |
| homeostatic | 9dpa | 50.01016318 | 15.88526048 | 32.94771183 | -1.652315853 |
| homeostatic | 9dpa | 59.20644699 | 75.29515291 | 67.25079995 | 0.348888576 |
| homeostatic | 9dpa | 1.664005962 | 22.63646379 | 12.15023487 | 3.774448174 |
| homeostatic | 9dpa | 96.73657086 | 18.8730436 | 57.80480723 | -2.352905772 |
| homeostatic | 9dpa | 621.8405413 | 676.638155 | 649.2393481 | 0.125178138 |
| homeostatic | 9dpa | 36.44824894 | 27.18350034 | 31.81587464 | -0.440525957 |
| homeostatic | 9dpa | 29.79181452 | 51.11476643 | 40.45329047 | 0.781732464 |
| homeostatic | 9dpa | 379.6918445 | 507.2847079 | 443.4882762 | 0.417952907 |
| homeostatic | 9dpa | 598.07538 | 721.381824 | 659.728602 | 0.272837006 |
| homeostatic | 9dpa | 68.24663975 | 29.3780326 | 48.81233617 | -1.22358716 |

| | | | | | |
|---|---|---|---|---|---|
| homeostatic | 9dpa | 38.58944703 | 66.57573206 | 52.58258954 | 0.781357038 |
| homeostatic | 9dpa | 147.587615 | 122.4488939 | 135.0182544 | -0.278059636 |
| homeostatic | 9dpa | 191.4480861 | 159.044397 | 175.2462415 | -0.274103226 |
| homeostatic | 9dpa | 50.15488632 | 35.22517928 | 42.6900328 | -0.500179909 |
| homeostatic | 9dpa | 216.0508677 | 160.0687095 | 188.0597886 | -0.428817283 |
| homeostatic | 9dpa | 24.95489587 | 49.41655479 | 37.18572533 | 0.979046985 |
| homeostatic | 9dpa | 33.22813525 | 94.29961052 | 63.76387288 | 1.50435238 |
| homeostatic | 9dpa | 156.2052847 | 325.3192311 | 240.7622579 | 1.057146294 |
| homeostatic | 9dpa | 94.81090192 | 63.50425231 | 79.15757712 | -0.570135515 |
| homeostatic | 9dpa | 23.50627997 | 35.36197339 | 29.43412668 | 0.598930003 |
| homeostatic | 9dpa | 90.47024201 | 73.36215169 | 81.91619685 | -0.307932866 |
| homeostatic | 9dpa | 364.6117319 | 470.6655351 | 417.6386335 | 0.369324918 |
| homeostatic | 9dpa | 148.6701235 | 91.35026344 | 120.0101935 | -0.703899559 |
| homeostatic | 9dpa | 31.30947452 | 43.50404672 | 37.40676062 | 0.479663175 |
| homeostatic | 9dpa | 27.28592954 | 49.69302318 | 38.48947636 | 0.86478185 |
| homeostatic | 9dpa | 53.94606518 | 41.70267921 | 47.82437219 | -0.376911513 |
| homeostatic | 9dpa | 51.91902647 | 64.85094767 | 58.38498707 | 0.333160682 |
| homeostatic | 9dpa | 491.8741484 | 379.1302267 | 435.5021875 | -0.376946777 |
| homeostatic | 9dpa | 266.1455008 | 218.8799537 | 242.5127273 | -0.283748091 |
| homeostatic | 9dpa | 90.24427403 | 69.94727855 | 80.09577629 | -0.377002376 |
| homeostatic | 9dpa | 8217.268841 | 7623.022598 | 7920.145719 | -0.107937875 |
| homeostatic | 9dpa | 101.4088861 | 13.70200404 | 57.55544506 | -2.887269633 |
| homeostatic | 9dpa | 173.1841482 | 213.5949917 | 193.38957 | 0.299160041 |
| homeostatic | 9dpa | 75.47379216 | 63.22704539 | 69.35041877 | -0.260900921 |
| homeostatic | 9dpa | 36.50529931 | 21.66582024 | 29.08555977 | -0.753179212 |
| homeostatic | 9dpa | 103.5590271 | 63.64489358 | 83.60196034 | -0.701926148 |
| homeostatic | 9dpa | 34.02137294 | 25.444184 | 29.73277847 | -0.408991956 |
| homeostatic | 9dpa | 57.10855379 | 46.34345072 | 51.72600226 | -0.293692119 |
| homeostatic | 9dpa | 158.7151779 | 124.162549 | 141.4388634 | -0.355556861 |
| homeostatic | 9dpa | 130.3857269 | 102.9588795 | 116.6723032 | -0.342185181 |
| homeostatic | 9dpa | 12.8561727 | 44.28483883 | 28.57050577 | 1.786014817 |
| homeostatic | 9dpa | 8.245935736 | 43.95596786 | 26.1009518 | 2.415324854 |
| homeostatic | 9dpa | 16.99995587 | 50.58049618 | 33.79022602 | 1.576940622 |
| homeostatic | 9dpa | 906.6063174 | 821.6674455 | 864.1368814 | -0.14203622 |
| homeostatic | 9dpa | 376.0734257 | 323.9113402 | 349.9923829 | -0.218474077 |
| homeostatic | 9dpa | 471.3353922 | 531.1825709 | 501.2589816 | 0.175162062 |
| homeostatic | 9dpa | 541.4380607 | 193.1613523 | 367.2997065 | -1.487732361 |
| homeostatic | 9dpa | 361.2209149 | 478.5500293 | 419.8854721 | 0.403470523 |
| homeostatic | 9dpa | 159.8460089 | 31.24340234 | 95.5447056 | -2.35083107 |
| homeostatic | 9dpa | 391.7383124 | 337.8585755 | 364.7984439 | -0.216499058 |
| homeostatic | 9dpa | 37.4390696 | 27.48475573 | 32.46191267 | -0.434262938 |
| homeostatic | 9dpa | 150.4855484 | 190.9585281 | 170.7220383 | 0.345977744 |
| homeostatic | 9dpa | 78.21071327 | 107.0335435 | 92.62212839 | 0.446733922 |
| homeostatic | 9dpa | 104.8514557 | 232.5314813 | 168.6914685 | 1.150304647 |
| homeostatic | 9dpa | 66.329869 | 51.55348477 | 58.94167688 | -0.380087945 |

| | | | | | |
|---|---|---|---|---|---|
| homeostatic | 9dpa | 63.39950884 | 41.30383563 | 52.35167223 | -0.61534507 |
| homeostatic | 9dpa | 128.7762664 | 200.2151064 | 164.4956864 | 0.634853022 |
| homeostatic | 9dpa | 45.54751139 | 23.00618944 | 34.27685041 | -0.997382988 |
| homeostatic | 9dpa | 112.1114333 | 144.3899821 | 128.2507077 | 0.362316123 |
| homeostatic | 9dpa | 78.23157779 | 96.08558493 | 87.15858136 | 0.301569919 |
| homeostatic | 9dpa | 540.0691541 | 499.7727571 | 519.9209556 | -0.107354945 |
| homeostatic | 9dpa | 49.7883781 | 75.75011124 | 62.76924467 | 0.609604117 |
| homeostatic | 9dpa | 28.51826245 | 6.0062921 | 17.26227728 | -2.249860777 |
| homeostatic | 9dpa | 21.7425504 | 31.93201876 | 26.83728458 | 0.548767071 |
| homeostatic | 9dpa | 7.210692501 | 50.41450082 | 28.81259666 | 2.809313202 |
| homeostatic | 9dpa | 57.22498994 | 41.13609626 | 49.1805431 | -0.464907066 |
| homeostatic | 9dpa | 307.9144127 | 103.7269882 | 205.8207005 | -1.571221311 |
| homeostatic | 9dpa | 220.021631 | 148.3342139 | 184.1779225 | -0.566688667 |
| homeostatic | 9dpa | 235.8315571 | 194.7735291 | 215.3025431 | -0.282557086 |
| homeostatic | 9dpa | 77.06421442 | 133.9745985 | 105.5194064 | 0.794497445 |
| homeostatic | 9dpa | 30.37414682 | 14.58279837 | 22.4784726 | -1.046582865 |
| homeostatic | 9dpa | 117.9029806 | 67.53937896 | 92.72117978 | -0.797465406 |
| homeostatic | 9dpa | 117.9029806 | 67.53937896 | 92.72117978 | -0.797465406 |
| homeostatic | 9dpa | 1750.594826 | 1525.945916 | 1638.270371 | -0.197876941 |
| homeostatic | 9dpa | 61.3209639 | 44.96790196 | 53.14443293 | -0.433309824 |
| homeostatic | 9dpa | 33.34673879 | 4.822371325 | 19.08455506 | -2.795049316 |
| homeostatic | 9dpa | 92.51195809 | 58.80565816 | 75.65880813 | -0.652581861 |
| homeostatic | 9dpa | 20.4400027 | 44.92381385 | 32.68190828 | 1.140817461 |
| homeostatic | 9dpa | 66.02102789 | 45.9130774 | 55.96705264 | -0.532721016 |
| homeostatic | 9dpa | 63.28256185 | 46.19044812 | 54.73650499 | -0.438012417 |
| homeostatic | 9dpa | 187.1055202 | 351.676512 | 269.3910161 | 0.910984414 |
| homeostatic | 9dpa | 1457.485719 | 1739.861641 | 1598.67368 | 0.254865487 |
| homeostatic | 9dpa | 174.6417378 | 201.2270285 | 187.9343831 | 0.21077743 |
| homeostatic | 9dpa | 193.7285334 | 242.3300041 | 218.0292687 | 0.319044092 |
| homeostatic | 9dpa | 6040.201531 | 7709.315514 | 6874.758522 | 0.352148446 |
| homeostatic | 9dpa | 44.58845689 | 5.723891929 | 25.15617441 | -2.956857645 |
| homeostatic | 9dpa | 87.8159586 | 104.3289998 | 96.0724792 | 0.250661101 |
| homeostatic | 9dpa | 40.37340471 | 29.01266487 | 34.69303479 | -0.486066615 |
| homeostatic | 9dpa | 104.5437533 | 158.3959749 | 131.4698641 | 0.603751909 |
| homeostatic | 9dpa | 24.70023345 | 37.63521654 | 31.167725 | 0.612865923 |
| homeostatic | 9dpa | 4.714683558 | 57.2873822 | 31.00103288 | 3.606833912 |
| homeostatic | 9dpa | 703.1546893 | 913.5394244 | 808.3470569 | 0.378685795 |
| homeostatic | 9dpa | 15.18464942 | 76.13589764 | 45.66027353 | 2.326398934 |
| homeostatic | 9dpa | 958.7958745 | 1087.705614 | 1023.250744 | 0.183615297 |
| homeostatic | 9dpa | 69.25539696 | 43.1315061 | 56.19345153 | -0.689852523 |
| homeostatic | 9dpa | 297.4121603 | 359.7219755 | 328.5670679 | 0.274782133 |
| homeostatic | 9dpa | 885.4564559 | 975.4240152 | 930.4402356 | 0.138737172 |
| homeostatic | 9dpa | 72.32306921 | 43.84510074 | 58.08408498 | -0.723625554 |
| homeostatic | 9dpa | 326.5911532 | 426.8922325 | 376.7416929 | 0.386621139 |
| homeostatic | 9dpa | 158.5370377 | 123.4514601 | 140.9942489 | -0.367322917 |

| | | | | | |
|---|---|---|---|---|---|
| homeostatic | 9dpa | 261.587387 | 111.4632092 | 186.5252981 | -1.231811166 |
| homeostatic | 9dpa | 1205.190702 | 996.2494155 | 1100.720059 | -0.275428911 |
| homeostatic | 9dpa | 356.8632239 | 255.4257825 | 306.1445032 | -0.480866282 |
| homeostatic | 9dpa | 255.393937 | 281.0142312 | 268.2040841 | 0.135490262 |
| homeostatic | 9dpa | 670.3786539 | 565.7157661 | 618.04721 | -0.242638475 |
| homeostatic | 9dpa | 4.992017885 | 128.6955681 | 66.84379298 | 4.690117941 |
| homeostatic | 9dpa | 66.24478644 | 54.29725787 | 60.27102216 | -0.278391731 |
| homeostatic | 9dpa | 116.8685079 | 92.78749964 | 104.8280038 | -0.327226317 |
| homeostatic | 9dpa | 73.4510409 | 44.99176316 | 59.22140203 | -0.71078023 |
| homeostatic | 9dpa | 316.3970686 | 200.4155956 | 258.4063321 | -0.657658047 |
| homeostatic | 9dpa | 668.2974995 | 483.6214802 | 575.9594898 | -0.466084589 |
| homeostatic | 9dpa | 163.2201744 | 195.1251549 | 179.1726646 | 0.26020139 |
| homeostatic | 9dpa | 193.2109157 | 150.2710832 | 171.7409995 | -0.367996873 |
| homeostatic | 9dpa | 180.5089574 | 118.0242554 | 149.2666064 | -0.61665376 |
| homeostatic | 9dpa | 60.08386685 | 15.97299335 | 38.0284301 | -1.908324443 |
| homeostatic | 9dpa | 80.56491062 | 251.4397224 | 166.0023165 | 1.642120819 |
| homeostatic | 9dpa | 103.1144325 | 315.8829466 | 209.4986896 | 1.614667259 |
| homeostatic | 9dpa | 243.9931593 | 150.6830611 | 197.3381102 | -0.694298975 |
| homeostatic | 9dpa | 75.93888882 | 36.5234945 | 56.23119166 | -1.049284829 |
| homeostatic | 9dpa | 418.1773425 | 300.3969978 | 359.2871701 | -0.476467118 |
| homeostatic | 9dpa | 811.3477756 | 938.5457791 | 874.9467773 | 0.210869233 |
| homeostatic | 9dpa | 311.6793094 | 282.3225781 | 297.0009438 | -0.146559275 |
| homeostatic | 9dpa | 252.1243366 | 203.8636605 | 227.9939985 | -0.306765867 |
| homeostatic | 9dpa | 14845.29181 | 16829.47206 | 15837.38193 | 0.181140839 |
| homeostatic | 9dpa | 41.47351664 | 25.05259592 | 33.26305628 | -0.73628301 |
| homeostatic | 9dpa | 133.4404898 | 94.29570186 | 113.8680958 | -0.501696325 |
| homeostatic | 9dpa | 1023.383208 | 914.8310988 | 969.1071533 | -0.161617201 |
| homeostatic | 9dpa | 28.13340657 | 11.64675648 | 19.89008152 | -1.275991315 |
| homeostatic | 9dpa | 215.502519 | 183.5979291 | 199.5502241 | -0.229012195 |
| homeostatic | 9dpa | 3280.817159 | 3663.070834 | 3471.943996 | 0.159782118 |
| homeostatic | 9dpa | 49.80466187 | 92.48627041 | 71.14546614 | 0.895435485 |
| homeostatic | 9dpa | 79.35904935 | 42.06019717 | 60.70962326 | -0.911256888 |
| homeostatic | 9dpa | 33.49743484 | 13.35967025 | 23.42855254 | -1.322879772 |
| homeostatic | 9dpa | 394.4964637 | 473.7140221 | 434.1052429 | 0.2674935 |
| homeostatic | 9dpa | 323.8015594 | 169.6518081 | 246.7266837 | -0.93206563 |
| homeostatic | 9dpa | 32.26733184 | 16.84481989 | 24.55607586 | -0.947575052 |
| homeostatic | 9dpa | 1746.159371 | 1903.261076 | 1824.710223 | 0.124892301 |
| homeostatic | 9dpa | 33.54757664 | 47.41331102 | 40.48044383 | 0.50152913 |
| homeostatic | 9dpa | 421.4318943 | 544.275516 | 482.8537051 | 0.371480507 |
| homeostatic | 9dpa | 132.2342801 | 83.57995112 | 107.9071156 | -0.663969977 |
| homeostatic | 9dpa | 17.90806818 | 80.58052162 | 49.2442949 | 2.166784558 |
| homeostatic | 9dpa | 1171.802108 | 1280.830622 | 1226.316365 | 0.129998018 |
| homeostatic | 9dpa | 1881.339911 | 1558.838429 | 1720.08917 | -0.270752186 |
| homeostatic | 9dpa | 100.4568404 | 62.32793023 | 81.39238534 | -0.68713822 |
| homeostatic | 9dpa | 17.70726602 | 63.94511415 | 40.82619008 | 1.852020859 |

| | | | | | |
|---|---|---|---|---|---|
| homeostatic | 9dpa | 4090.746307 | 2783.126386 | 3436.936346 | -0.555677468 |
| homeostatic | 9dpa | 93.22223618 | 75.68719633 | 84.45471625 | -0.305672779 |
| homeostatic | 9dpa | 259.0135954 | 222.3882039 | 240.7008997 | -0.218827786 |
| homeostatic | 9dpa | 23.16555777 | 37.11018357 | 30.13787067 | 0.67026669 |
| homeostatic | 9dpa | 37.84606513 | 24.78296446 | 31.3145148 | -0.624261991 |
| homeostatic | 9dpa | 222.9745194 | 112.1620123 | 167.5682659 | -0.989534458 |
| homeostatic | 9dpa | 139.5068598 | 231.1549042 | 185.330882 | 0.725772338 |
| homeostatic | 9dpa | 93.08955058 | 156.0206504 | 124.5551005 | 0.748670056 |
| homeostatic | 9dpa | 20.3249215 | 30.72644379 | 25.52568264 | 0.590400101 |
| homeostatic | 9dpa | 149.2270971 | 129.0219383 | 139.1245177 | -0.209118028 |
| homeostatic | 9dpa | 172.8114972 | 199.9137059 | 186.3626016 | 0.207153061 |
| homeostatic | 9dpa | 65.15385744 | 44.00395108 | 54.57890426 | -0.56297012 |
| homeostatic | 9dpa | 286.2961051 | 232.3258542 | 259.3109796 | -0.30243485 |
| homeostatic | 9dpa | 62.36910022 | 18.53111891 | 40.45010957 | -1.748076596 |
| homeostatic | 9dpa | 348.7846943 | 393.9293827 | 371.3570385 | 0.17665781 |
| homeostatic | 9dpa | 633.3291407 | 535.1081285 | 584.2186346 | -0.243303729 |
| homeostatic | 9dpa | 337.3440659 | 48.92507182 | 193.1345688 | -2.785757632 |
| homeostatic | 9dpa | 225.9440443 | 273.3422831 | 249.6431637 | 0.276799475 |
| homeostatic | 9dpa | 107.7405813 | 70.70296864 | 89.22177495 | -0.607744208 |
| homeostatic | 9dpa | 48.59937674 | 34.21291504 | 41.40614589 | -0.488551592 |
| homeostatic | 9dpa | 15.5717261 | 32.43145448 | 24.00159029 | 1.058871159 |
| homeostatic | 9dpa | 99.58676263 | 82.82150849 | 91.20413556 | -0.263532813 |
| homeostatic | 9dpa | 209.1722984 | 246.4348634 | 227.8035809 | 0.24197778 |
| homeostatic | 9dpa | 24.93683756 | 48.58821392 | 36.76252574 | 0.953530389 |
| homeostatic | 9dpa | 35.67380758 | 25.90343166 | 30.78861962 | -0.468046395 |
| homeostatic | 9dpa | 85.3490661 | 60.23763693 | 72.79335152 | -0.507968527 |
| homeostatic | 9dpa | 39.50227838 | 23.02573201 | 31.26400519 | -0.759681533 |
| homeostatic | 9dpa | 673.2281844 | 731.6104455 | 702.4193149 | 0.118192998 |
| homeostatic | 9dpa | 98.70966115 | 30.88796237 | 64.79881176 | -1.674813515 |
| homeostatic | 9dpa | 51.77436244 | 40.07086196 | 45.9226122 | -0.387737647 |
| homeostatic | 9dpa | 93.88213343 | 124.8344163 | 109.3582749 | 0.403563233 |
| homeostatic | 9dpa | 50.32105328 | 34.00330092 | 42.1621771 | -0.563203931 |
| homeostatic | 9dpa | 147.5334982 | 127.246776 | 137.3901371 | -0.222566613 |
| homeostatic | 9dpa | 20.54866192 | 36.64716159 | 28.59791175 | 0.830806137 |
| homeostatic | 9dpa | 123.4519396 | 156.6329866 | 140.0424631 | 0.338333958 |
| homeostatic | 9dpa | 56.8087977 | 25.70151681 | 41.25515726 | -1.145829011 |
| homeostatic | 9dpa | 113.5040038 | 80.84904405 | 97.17652392 | -0.486546929 |
| homeostatic | 9dpa | 38.37470327 | 9.117362809 | 23.74603304 | -2.079448353 |
| homeostatic | 9dpa | 50.5767687 | 31.18987739 | 40.88332305 | -0.701016135 |
| homeostatic | 9dpa | 158.3756469 | 114.648988 | 136.5123174 | -0.469477738 |
| homeostatic | 9dpa | 74.68630284 | 88.93099648 | 81.80864966 | 0.249774198 |
| homeostatic | 9dpa | 630.382481 | 538.5055862 | 584.4440336 | -0.224254015 |
| homeostatic | 9dpa | 340.5957442 | 255.5596201 | 298.0776821 | -0.41510382 |
| homeostatic | 9dpa | 1515.401876 | 1760.40744 | 1637.904658 | 0.216143185 |
| homeostatic | 9dpa | 62.60722865 | 40.36406702 | 51.48564784 | -0.640601533 |

| | | | | | |
|---|---|---|---|---|---|
| homeostatic | 9dpa | 58.26350561 | 39.94630766 | 49.10490664 | -0.547600062 |
| homeostatic | 9dpa | 64.71160318 | 46.61439473 | 55.66299896 | -0.471251778 |
| homeostatic | 9dpa | 397.4779837 | 432.1683668 | 414.8231752 | 0.115736797 |
| homeostatic | 9dpa | 682.2675775 | 561.4511513 | 621.8593644 | -0.280726688 |
| homeostatic | 9dpa | 39.07598863 | 61.27856051 | 50.17727457 | 0.649619884 |
| homeostatic | 9dpa | 28.01319374 | 46.55810728 | 37.28565051 | 0.732463331 |
| homeostatic | 9dpa | 199.4178703 | 143.9990746 | 171.7084724 | -0.465171476 |
| homeostatic | 9dpa | 28.41232456 | 85.0611813 | 56.73675293 | 1.578366561 |
| homeostatic | 9dpa | 252.9628454 | 70.59197287 | 161.7774091 | -1.83854944 |
| homeostatic | 9dpa | 74.92259705 | 93.36185809 | 84.14222757 | 0.321974556 |
| homeostatic | 9dpa | 155.0604755 | 79.23482589 | 117.1476507 | -0.968932173 |
| homeostatic | 9dpa | 29.57719397 | 20.88269457 | 25.22994427 | -0.50397574 |
| homeostatic | 9dpa | 544.2041223 | 729.6567367 | 636.9304295 | 0.422802796 |
| homeostatic | 9dpa | 192.9450361 | 65.58649441 | 129.2657652 | -1.55614266 |
| homeostatic | 9dpa | 147.8832243 | 173.7516941 | 160.8174592 | 0.238307469 |
| homeostatic | 9dpa | 176.1743925 | 110.1259371 | 143.1501648 | -0.674821366 |
| homeostatic | 9dpa | 1898.283568 | 2072.405981 | 1985.344775 | 0.128106512 |
| homeostatic | 9dpa | 62.82294022 | 42.30054448 | 52.56174235 | -0.565240201 |
| homeostatic | 9dpa | 63.97889746 | 78.19217432 | 71.08553589 | 0.297001713 |
| homeostatic | 9dpa | 887.5284309 | 979.8387992 | 933.6836151 | 0.144457274 |
| homeostatic | 9dpa | 114.5861207 | 208.3815725 | 161.4838466 | 0.861676922 |
| homeostatic | 9dpa | 36.50797989 | 23.54099229 | 30.02448609 | -0.619669784 |
| homeostatic | 9dpa | 246.7170733 | 357.2370447 | 301.977059 | 0.532875611 |
| homeostatic | 9dpa | 111.8786861 | 75.47009811 | 93.67439212 | -0.568454884 |
| homeostatic | 9dpa | 18.04144495 | 52.44374484 | 35.24259489 | 1.539077606 |
| homeostatic | 9dpa | 193.7914076 | 160.4447947 | 177.1181012 | -0.276908752 |
| homeostatic | 9dpa | 19.24181082 | 55.96745639 | 37.60463361 | 1.538213428 |
| homeostatic | 9dpa | 184.4196255 | 217.3991506 | 200.9093881 | 0.231906034 |
| homeostatic | 9dpa | 173.7066574 | 223.0644762 | 198.3855668 | 0.361418339 |
| homeostatic | 9dpa | 163.622803 | 275.8750169 | 219.7489099 | 0.752168079 |
| homeostatic | 9dpa | 243.3189406 | 182.6396873 | 212.979314 | -0.41145207 |
| homeostatic | 9dpa | 19.22615292 | 53.88084713 | 36.55350002 | 1.492509455 |
| homeostatic | 9dpa | 150.2288742 | 203.4669819 | 176.8479281 | 0.439718373 |
| homeostatic | 9dpa | 1938.926849 | 2103.255242 | 2021.091046 | 0.118109319 |
| homeostatic | 9dpa | 156.1073579 | 184.8029481 | 170.455153 | 0.244425249 |
| homeostatic | 9dpa | 1270.128739 | 1061.246405 | 1165.687572 | -0.259779458 |
| homeostatic | 9dpa | 72.71773002 | 47.33601411 | 60.02687206 | -0.616081013 |
| homeostatic | 9dpa | 64.54090427 | 51.23536355 | 57.88813391 | -0.348908522 |
| homeostatic | 9dpa | 253.1453816 | 189.9896013 | 221.5674914 | -0.416509004 |
| homeostatic | 9dpa | 438.6217383 | 583.5736659 | 511.0977021 | 0.413489366 |
| homeostatic | 9dpa | 40.52516635 | 30.66961003 | 35.59738819 | -0.415698781 |
| homeostatic | 9dpa | 66.80242922 | 23.5181954 | 45.16031231 | -1.500938707 |
| homeostatic | 9dpa | 38.54661095 | 29.37734596 | 33.96197845 | -0.385144964 |
| homeostatic | 9dpa | 762.6629466 | 859.0265342 | 810.8447404 | 0.1745004 |
| homeostatic | 9dpa | 39.26329111 | 8.788860928 | 24.02607602 | -2.145243237 |

| | | | | | |
|---|---|---|---|---|---|
| homeostatic | 9dpa | 105.3498468 | 165.3857769 | 135.3678118 | 0.651716922 |
| homeostatic | 9dpa | 726.6356155 | 632.3067987 | 679.4712071 | -0.197653118 |
| homeostatic | 9dpa | 359.7834392 | 406.5590223 | 383.1712307 | 0.174042567 |
| homeostatic | 9dpa | 260.3960943 | 337.5286898 | 298.9623921 | 0.373896026 |
| homeostatic | 9dpa | 131.9104296 | 149.6592998 | 140.7848647 | 0.188199255 |
| homeostatic | 9dpa | 22.72904199 | 101.7626035 | 62.24582274 | 2.163468716 |
| homeostatic | 9dpa | 9.094093617 | 61.99454642 | 35.54432002 | 2.769152511 |
| homeostatic | 9dpa | 29.31449829 | 44.49256308 | 36.90353068 | 0.61768897 |
| homeostatic | 9dpa | 1249.648201 | 2318.498483 | 1784.073342 | 0.89179754 |
| homeostatic | 9dpa | 109.7079208 | 60.53618997 | 85.12205536 | -0.852412948 |
| homeostatic | 9dpa | 132.7465525 | 10.51889527 | 71.63272386 | -3.650623943 |
| homeostatic | 9dpa | 796.2402377 | 886.2716498 | 841.2559437 | 0.154586801 |
| homeostatic | 9dpa | 195.2382083 | 96.88580223 | 146.0620053 | -1.009405533 |
| homeostatic | 9dpa | 326.7471966 | 289.1467836 | 307.9469901 | -0.182580981 |
| homeostatic | 9dpa | 433.5147478 | 356.1083628 | 394.8115553 | -0.286297561 |
| homeostatic | 9dpa | 26.70216305 | 12.9020858 | 19.80212443 | -1.030783064 |
| homeostatic | 9dpa | 22.68973726 | 7.143341927 | 14.91653959 | -1.67450603 |
| homeostatic | 9dpa | 75.11558549 | 61.53716768 | 68.32637658 | -0.300727421 |
| homeostatic | 9dpa | 7.218606904 | 57.1953337 | 32.2069703 | 2.989413585 |
| homeostatic | 9dpa | 207.3566187 | 175.684316 | 191.5204674 | -0.238433989 |
| homeostatic | 9dpa | 55.79656406 | 79.36826557 | 67.58241482 | 0.503077065 |
| homeostatic | 9dpa | 99.72770668 | 37.23960845 | 68.48365757 | -1.418983872 |
| homeostatic | 9dpa | 138.1469978 | 199.9298282 | 169.038413 | 0.534471533 |
| homeostatic | 9dpa | 354.8385534 | 294.0283828 | 324.4334681 | -0.271873349 |
| homeostatic | 9dpa | 488.4289111 | 759.5890371 | 624.0089741 | 0.638028489 |
| homeostatic | 9dpa | 64.82811117 | 133.4684899 | 99.14830055 | 1.040616844 |
| homeostatic | 9dpa | 59.4971114 | 48.02922227 | 53.76316683 | -0.308909626 |
| homeostatic | 9dpa | 30.82019499 | 19.80903295 | 25.31461397 | -0.630530416 |
| homeostatic | 9dpa | 30.50493184 | 50.67782565 | 40.59137875 | 0.731418093 |
| homeostatic | 9dpa | 51.1831786 | 24.36376876 | 37.77347368 | -1.061771892 |
| homeostatic | 9dpa | 51.1831786 | 24.36376876 | 37.77347368 | -1.061771892 |
| homeostatic | 9dpa | 200.223419 | 222.639459 | 211.431439 | 0.150616944 |
| homeostatic | 9dpa | 55.28826367 | 34.09609748 | 44.69218057 | -0.690570724 |
| homeostatic | 9dpa | 350.1258276 | 405.6226503 | 377.8742389 | 0.210809625 |
| homeostatic | 9dpa | 107.6539967 | 71.39428623 | 89.52414146 | -0.594467881 |
| homeostatic | 9dpa | 357.5979551 | 456.0843762 | 406.8411657 | 0.349353336 |
| homeostatic | 9dpa | 210.8581107 | 272.6234913 | 241.740801 | 0.368901308 |
| homeostatic | 9dpa | 450.9043297 | 647.3434503 | 549.12389 | 0.521125803 |
| homeostatic | 9dpa | 114.4749369 | 57.45801079 | 85.96647382 | -0.986697776 |
| homeostatic | 9dpa | 144.5165768 | 178.8010779 | 161.6588274 | 0.306194019 |
| homeostatic | 9dpa | 226.1497918 | 191.9540244 | 209.0519081 | -0.235434934 |
| homeostatic | 9dpa | 80.22641131 | 60.2792302 | 70.25282076 | -0.419952763 |
| homeostatic | 9dpa | 93.46914686 | 42.46816487 | 67.96865587 | -1.131909804 |
| homeostatic | 9dpa | 34.49775398 | 94.1468934 | 64.32232369 | 1.445782136 |
| homeostatic | 9dpa | 78.85120204 | 63.13480772 | 70.99300488 | -0.320989317 |

| | | | | | |
|---|---|---|---|---|---|
| homeostatic | 9dpa | 174.1026682 | 244.1598939 | 209.131281 | 0.487675753 |
| homeostatic | 9dpa | 66.11168697 | 81.65117757 | 73.88143227 | 0.311683958 |
| homeostatic | 9dpa | 25.96151908 | 35.91472079 | 30.93811993 | 0.454448779 |
| homeostatic | 9dpa | 46.3571642 | 33.71643997 | 40.03680209 | -0.457693201 |
| homeostatic | 9dpa | 71.46821665 | 84.57476536 | 78.021491 | 0.235066392 |
| homeostatic | 9dpa | 147.0222399 | 119.6725509 | 133.3473954 | -0.293026977 |
| homeostatic | 9dpa | 464.0284448 | 527.2153353 | 495.62189 | 0.184416352 |
| homeostatic | 9dpa | 33.54238244 | 48.4179879 | 40.98018517 | 0.541215114 |
| homeostatic | 9dpa | 26.72064771 | 11.91946656 | 19.32005714 | -1.183152748 |
| homeostatic | 9dpa | 149.3384389 | 187.4425206 | 168.3904797 | 0.324324175 |
| homeostatic | 9dpa | 879.4094796 | 1213.484194 | 1046.446837 | 0.464395535 |
| homeostatic | 9dpa | 1957.230735 | 2222.940261 | 2090.085498 | 0.184504164 |
| homeostatic | 9dpa | 552.8747978 | 606.5034233 | 579.6891106 | 0.133630106 |
| homeostatic | 9dpa | 57.58260565 | 18.13639733 | 37.85950149 | -1.664961796 |
| homeostatic | 9dpa | 969.6722147 | 1258.067771 | 1113.869993 | 0.37585344 |
| homeostatic | 9dpa | 50.7518187 | 19.35700543 | 35.05441206 | -1.390913949 |
| homeostatic | 9dpa | 314.2274772 | 419.1771879 | 366.7023326 | 0.414669445 |
| homeostatic | 9dpa | 47.14683558 | 601.7858528 | 324.4663442 | 3.674362666 |
| homeostatic | 9dpa | 499.4971298 | 419.566797 | 459.5319634 | -0.252189755 |
| homeostatic | 9dpa | 15.77444593 | 30.3816487 | 23.07804732 | 0.949470138 |
| homeostatic | 9dpa | 143.9649595 | 73.18367411 | 108.5743168 | -0.97907076 |
| homeostatic | 9dpa | 87.03062195 | 71.30534588 | 79.16798392 | -0.294322424 |
| homeostatic | 9dpa | 22.48671582 | 100.6927838 | 61.58974981 | 2.160291291 |
| homeostatic | 9dpa | 12795.83238 | 14342.98773 | 13569.41006 | 0.164885321 |
| homeostatic | 9dpa | 186.3337971 | 60.99241107 | 123.6631041 | -1.607961509 |
| homeostatic | 9dpa | 117.4562347 | 71.8835092 | 94.66987197 | -0.713084329 |
| homeostatic | 9dpa | 780.2962382 | 1022.711254 | 901.503746 | 0.389834854 |
| homeostatic | 9dpa | 412.4642449 | 271.9399996 | 342.2021222 | -0.601472325 |
| homeostatic | 9dpa | 148.2187694 | 114.9508385 | 131.5848039 | -0.368831399 |
| homeostatic | 9dpa | 84.90153139 | 68.7458028 | 76.8236671 | -0.317802018 |
| homeostatic | 9dpa | 16444.74764 | 15225.85776 | 15835.3027 | -0.111124225 |
| homeostatic | 9dpa | 38.33767289 | 25.47814944 | 31.90791117 | -0.575457472 |
| homeostatic | 9dpa | 40.47332684 | 12.91300402 | 26.69316543 | -1.658311137 |
| homeostatic | 9dpa | 58.63874898 | 47.60486403 | 53.12180651 | -0.292127863 |
| homeostatic | 9dpa | 49.31680888 | 73.3072983 | 61.31205359 | 0.573602267 |
| homeostatic | 9dpa | 49.71254387 | 73.29896477 | 61.50575432 | 0.55213897 |
| homeostatic | 9dpa | 39.18508179 | 75.93837741 | 57.5617296 | 0.958614956 |
| homeostatic | 9dpa | 140.4885032 | 98.80952692 | 119.6490151 | -0.500434332 |
| homeostatic | 9dpa | 648.9174168 | 482.6372769 | 565.7773468 | -0.428329751 |
| homeostatic | 9dpa | 784.9895966 | 919.1962398 | 852.0929182 | 0.230119206 |
| homeostatic | 9dpa | 186.5063269 | 212.1991433 | 199.3527351 | 0.190748286 |
| homeostatic | 9dpa | 189.4133089 | 244.1996069 | 216.8064579 | 0.37099412 |
| homeostatic | 9dpa | 114.8328694 | 600.5527885 | 357.6928289 | 2.386995728 |
| homeostatic | 9dpa | 27.87687088 | 40.97104695 | 34.42395891 | 0.555074731 |
| homeostatic | 9dpa | 72.91200412 | 129.8158179 | 101.363911 | 0.831252837 |

| | | | | | |
|---|---|---|---|---|---|
| homeostatic | 9dpa | 33.52671495 | 4.961070427 | 19.24389269 | -2.754844072 |
| homeostatic | 9dpa | 46.51348645 | 60.196271 | 53.35487873 | 0.369010284 |
| homeostatic | 9dpa | 18.35682827 | 97.51851816 | 57.93767322 | 2.410820768 |
| homeostatic | 9dpa | 118.8156329 | 144.3388714 | 131.5772521 | 0.269824675 |
| homeostatic | 9dpa | 100.5111329 | 61.38398175 | 80.94755731 | -0.712700526 |
| homeostatic | 9dpa | 459.6676304 | 618.734177 | 539.2009037 | 0.427622441 |
| homeostatic | 9dpa | 211.8640356 | 255.1071332 | 233.4855844 | 0.269994281 |
| homeostatic | 9dpa | 73.95898895 | 49.27477313 | 61.61688104 | -0.595842002 |
| homeostatic | 9dpa | 809.429546 | 908.3043906 | 858.8669683 | 0.167922656 |
| homeostatic | 9dpa | 76.21741703 | 60.55828298 | 68.38785 | -0.337366346 |
| homeostatic | 9dpa | 3908.344528 | 3637.780416 | 3773.062472 | -0.103085601 |
| homeostatic | 9dpa | 45.2209562 | 19.8425384 | 32.5317473 | -1.193307652 |
| homeostatic | 9dpa | 5.411980197 | 66.3790761 | 35.89552815 | 3.610209579 |
| homeostatic | 9dpa | 35.44036622 | 17.53464317 | 26.4875047 | -1.012836974 |
| homeostatic | 9dpa | 372.1831959 | 326.7839115 | 349.4835537 | -0.18860371 |
| homeostatic | 9dpa | 271.5441376 | 244.3823832 | 257.9632604 | -0.154246485 |
| homeostatic | 9dpa | 8399.665447 | 9102.023177 | 8750.844312 | 0.116287697 |
| homeostatic | 9dpa | 3.156988448 | 37.42274816 | 20.2898683 | 3.556114069 |
| homeostatic | 9dpa | 7.275274893 | 48.77631118 | 28.02579303 | 2.744331556 |
| homeostatic | 9dpa | 262.706146 | 344.8645025 | 303.7853243 | 0.392337123 |
| homeostatic | 9dpa | 149.6198735 | 181.9508833 | 165.7853784 | 0.282111491 |
| homeostatic | 9dpa | 400.4953138 | 475.1421637 | 437.8187388 | 0.245673969 |
| homeostatic | 9dpa | 702.9176348 | 562.0098295 | 632.4637321 | -0.320666365 |
| homeostatic | 9dpa | 219.1681855 | 165.9019784 | 192.535082 | -0.405501201 |
| homeostatic | 9dpa | 79.11728107 | 144.0424309 | 111.579856 | 0.865285701 |
| homeostatic | 9dpa | 7.333795134 | 52.8538057 | 30.09380042 | 2.844105607 |
| homeostatic | 9dpa | 290.5562776 | 211.3358885 | 250.946083 | -0.459004973 |
| homeostatic | 9dpa | 100.8080694 | 70.80142026 | 85.80474482 | -0.51124586 |
| homeostatic | 9dpa | 28.21810392 | 42.19825123 | 35.20817757 | 0.572068353 |
| homeostatic | 9dpa | 1347.194026 | 1212.726681 | 1279.960353 | -0.151120849 |
| homeostatic | 9dpa | 165.5818306 | 121.9014519 | 143.7416413 | -0.436473898 |
| homeostatic | 9dpa | 479.0776407 | 534.4432425 | 506.7604416 | 0.15766995 |
| homeostatic | 9dpa | 190.5187188 | 157.6591408 | 174.0889298 | -0.279138076 |
| homeostatic | 9dpa | 70.53017116 | 52.25283828 | 61.39150472 | -0.440577782 |
| homeostatic | 9dpa | 18.58139991 | 141.0053661 | 79.79338301 | 2.924879925 |
| homeostatic | 9dpa | 50.95851 | 66.93542206 | 58.94696603 | 0.383731788 |
| homeostatic | 9dpa | 97.70171568 | 49.99369662 | 73.84770615 | -0.958737266 |
| homeostatic | 9dpa | 176.1755131 | 146.4530182 | 161.3142656 | -0.258067616 |
| homeostatic | 9dpa | 134.2831316 | 86.0046239 | 110.1438777 | -0.646435889 |
| homeostatic | 9dpa | 370.521792 | 290.6591233 | 330.5904577 | -0.346445573 |
| homeostatic | 9dpa | 96.16336293 | 36.30016816 | 66.23176554 | -1.40286338 |
| homeostatic | 9dpa | 110.9062284 | 15.11945273 | 63.01284055 | -2.874383778 |
| homeostatic | 9dpa | 270.4864396 | 198.2457915 | 234.3661156 | -0.44734957 |
| homeostatic | 9dpa | 63.49905907 | 115.5636022 | 89.53133064 | 0.866448186 |
| homeostatic | 9dpa | 27.23397552 | 77.18028864 | 52.20713208 | 1.502253963 |

| | | | | | |
|---|---|---|---|---|---|
| homeostatic | 9dpa | 124.0322138 | 184.2819929 | 154.1571034 | 0.573798922 |
| homeostatic | 9dpa | 9.007695735 | 25.2790798 | 17.14338777 | 1.493303789 |
| homeostatic | 9dpa | 93.77862791 | 64.1823705 | 78.9804992 | -0.55630118 |
| homeostatic | 9dpa | 125.9736133 | 143.5841903 | 134.7789018 | 0.181885122 |
| homeostatic | 9dpa | 198.729391 | 241.015159 | 219.872275 | 0.275021318 |
| homeostatic | 9dpa | 36.14949021 | 8.577501687 | 22.36349595 | -2.066491195 |
| homeostatic | 9dpa | 16.9602587 | 32.08483307 | 24.52254588 | 0.9298202 |
| homeostatic | 9dpa | 5406.907053 | 5892.053766 | 5649.480409 | 0.123878173 |
| homeostatic | 9dpa | 113.8811345 | 166.912908 | 140.3970212 | 0.553249616 |
| homeostatic | 9dpa | 72.52258368 | 39.72362818 | 56.12310593 | -0.871858879 |
| homeostatic | 9dpa | 123.9228706 | 15.76876046 | 69.84581554 | -2.970036519 |
| homeostatic | 9dpa | 106.4560402 | 84.91396746 | 95.68500384 | -0.332571977 |
| homeostatic | 9dpa | 35.06237985 | 62.73670308 | 48.89954147 | 0.839420347 |
| homeostatic | 9dpa | 73.7788456 | 56.45298142 | 65.11591351 | -0.404608017 |
| homeostatic | 9dpa | 206.3238386 | 158.6477686 | 182.4858036 | -0.37951277 |
| homeostatic | 9dpa | 1342.408941 | 1128.009324 | 1235.209133 | -0.251579428 |
| homeostatic | 9dpa | 32.99863204 | 24.16611663 | 28.58237434 | -0.43803989 |
| homeostatic | 9dpa | 13.11630708 | 24.37223214 | 18.74426961 | 0.914348171 |
| homeostatic | 9dpa | 45.15574652 | 71.74276719 | 58.44925686 | 0.671255976 |
| homeostatic | 9dpa | 1136.268933 | 1228.502362 | 1182.385647 | 0.114694416 |
| homeostatic | 9dpa | 309.1793563 | 408.6349672 | 358.9071618 | 0.398843452 |
| homeostatic | 9dpa | 785.1064075 | 283.0297571 | 534.0680823 | -1.472381024 |
| homeostatic | 9dpa | 41.14975189 | 21.47610118 | 31.31292654 | -0.923322513 |
| homeostatic | 9dpa | 27.88933318 | 124.5321473 | 76.21074021 | 2.156821959 |
| homeostatic | 9dpa | 683.7882768 | 840.7200905 | 762.2541836 | 0.299326039 |
| homeostatic | 9dpa | 219.4881858 | 263.546439 | 241.5173124 | 0.265554096 |
| homeostatic | 9dpa | 979.7239875 | 1068.877017 | 1024.300502 | 0.12627478 |
| homeostatic | 9dpa | 14.86214643 | 63.44503405 | 39.15359024 | 2.089924648 |
| homeostatic | 9dpa | 9.873587355 | 69.17895968 | 39.52627352 | 2.807893953 |
| homeostatic | 9dpa | 7435.087748 | 6785.427322 | 7110.257535 | -0.132039713 |
| homeostatic | 9dpa | 228.3571608 | 201.7985969 | 215.0778788 | -0.18155791 |
| homeostatic | 9dpa | 964.3587545 | 1336.662833 | 1150.510794 | 0.471941752 |
| homeostatic | 9dpa | 320.6316161 | 458.9887772 | 389.8101966 | 0.517011454 |
| homeostatic | 9dpa | 2667.925614 | 3574.730234 | 3121.327924 | 0.421952453 |
| homeostatic | 9dpa | 612.6151787 | 445.8379617 | 529.2265702 | -0.458684824 |
| homeostatic | 9dpa | 40.62429464 | 9.390438683 | 25.00736666 | -2.09832498 |
| homeostatic | 9dpa | 38.62782799 | 19.64901591 | 29.13842195 | -0.970770636 |
| homeostatic | 9dpa | 104.3887127 | 148.9559268 | 126.6723198 | 0.514488078 |
| homeostatic | 9dpa | 16.91920674 | 34.20859924 | 25.56390299 | 1.019921888 |
| homeostatic | 9dpa | 117.0933225 | 210.9954529 | 164.0443877 | 0.848204857 |
| homeostatic | 9dpa | 5.564274103 | 36.92339846 | 21.24383628 | 2.735678061 |
| homeostatic | 9dpa | 61.59949934 | 48.87856906 | 55.2390342 | -0.339284061 |
| homeostatic | 9dpa | 1798.58998 | 2066.763974 | 1932.676977 | 0.199622104 |
| homeostatic | 9dpa | 66.68072809 | 33.50575248 | 50.09324029 | -0.995710649 |
| homeostatic | 9dpa | 36.29162161 | 26.64462204 | 31.46812182 | -0.445314904 |

| | | | | | |
|---|---|---|---|---|---|
| homeostatic | 9dpa | 9.98403577 | 69.27588469 | 39.62996023 | 2.797971587 |
| homeostatic | 9dpa | 42.49863982 | 124.9010198 | 83.6998298 | 1.553736045 |
| homeostatic | 9dpa | 336.5406629 | 290.7646041 | 313.6526335 | -0.214124244 |
| homeostatic | 9dpa | 39.54228111 | 25.55886999 | 32.55057555 | -0.627444645 |
| homeostatic | 9dpa | 27.0746002 | 15.7601098 | 21.417355 | -0.764118998 |
| homeostatic | 9dpa | 236.3844344 | 179.1869569 | 207.7856956 | -0.403966465 |
| homeostatic | 9dpa | 55.66942873 | 39.04114812 | 47.35528842 | -0.492069448 |
| homeostatic | 9dpa | 814.1650172 | 911.512286 | 862.8386516 | 0.16476169 |
| homeostatic | 9dpa | 65.97483273 | 42.41531591 | 54.19507432 | -0.637010438 |
| homeostatic | 9dpa | 40.5152879 | 26.40872914 | 33.46200852 | -0.630663282 |
| homeostatic | 9dpa | 74.54953025 | 119.9616224 | 97.25557631 | 0.688591554 |
| homeostatic | 9dpa | 40.90478035 | 13.10134556 | 27.00306296 | -1.648554266 |
| homeostatic | 9dpa | 50.51861418 | 40.95118795 | 45.73490107 | -0.313968348 |
| homeostatic | 9dpa | 24.86539105 | 42.63188863 | 33.74863984 | 0.787416629 |
| homeostatic | 9dpa | 24.86539105 | 42.63188863 | 33.74863984 | 0.787416629 |
| homeostatic | 9dpa | 24.86539105 | 42.63188863 | 33.74863984 | 0.787416629 |
| homeostatic | 9dpa | 277.7591295 | 210.3654311 | 244.0622803 | -0.39699461 |
| homeostatic | 9dpa | 527.2114697 | 586.3014586 | 556.7564642 | 0.157510608 |
| homeostatic | 9dpa | 6.495781155 | 79.89668882 | 43.19623499 | 3.6200276 |
| homeostatic | 9dpa | 3858.518044 | 4056.824583 | 3957.671313 | 0.073436312 |
| homeostatic | 9dpa | 41.32754446 | 14.46566945 | 27.89660696 | -1.519842309 |
| homeostatic | 9dpa | 33.41938925 | 22.00929018 | 27.71433971 | -0.606562014 |
| homeostatic | 9dpa | 65.1881656 | 40.51991229 | 52.85403895 | -0.675660444 |
| homeostatic | 9dpa | 14253.1832 | 17545.8367 | 15899.50995 | 0.299883198 |
| homeostatic | 9dpa | 88.54213837 | 43.1973552 | 65.86974679 | -1.040701134 |
| homeostatic | 9dpa | 25.37042915 | 3.461905772 | 14.41616746 | -2.859602519 |
| homeostatic | 9dpa | 35.22569227 | 25.32386966 | 30.27478097 | -0.469641328 |
| homeostatic | 9dpa | 85.25653836 | 117.9530924 | 101.6048154 | 0.478589203 |
| homeostatic | 9dpa | 343.8078506 | 259.72269 | 301.7652703 | -0.403005954 |
| homeostatic | 9dpa | 59.96569643 | 90.73625186 | 75.35097414 | 0.60361156 |
| homeostatic | 9dpa | 46.03572244 | 60.02930441 | 53.03251342 | 0.380119203 |
| homeostatic | 9dpa | 24.77673034 | 6.990043143 | 15.88338674 | -1.82861032 |
| homeostatic | 9dpa | 51.89437239 | 17.73268174 | 34.81352706 | -1.540407579 |
| homeostatic | 9dpa | 24.12871479 | 36.93578719 | 30.53225099 | 0.624833989 |
| homeostatic | 9dpa | 287.7511765 | 348.8260847 | 318.2886306 | 0.274484905 |
| homeostatic | 9dpa | 80.37177134 | 48.573388 | 64.47257967 | -0.713289115 |
| homeostatic | 9dpa | 416.8438632 | 476.7674103 | 446.8056368 | 0.194344731 |
| homeostatic | 9dpa | 283.8935688 | 238.267923 | 261.0807459 | -0.254687476 |
| homeostatic | 9dpa | 91.41176151 | 30.31462439 | 60.86319295 | -1.597721432 |
| homeostatic | 9dpa | 83.2731441 | 6.852843461 | 45.06299378 | -3.604945352 |
| homeostatic | 9dpa | 81.0205069 | 50.94961245 | 65.98505967 | -0.661837281 |
| homeostatic | 9dpa | 3967.366566 | 3178.785841 | 3573.076203 | -0.319989222 |
| homeostatic | 9dpa | 32.68200016 | 17.47613572 | 25.07906794 | -0.90217541 |
| homeostatic | 9dpa | 61.36559642 | 22.69970954 | 42.03265298 | -1.439837642 |
| homeostatic | 9dpa | 677.7862407 | 591.6145023 | 634.7003715 | -0.195070764 |

| | | | | | |
|---|---|---|---|---|---|
| homeostatic | 9dpa | 14.53792906 | 35.61965475 | 25.07879191 | 1.287087369 |
| homeostatic | 9dpa | 72.41205125 | 37.20599779 | 54.80902452 | -0.970841929 |
| homeostatic | 9dpa | 88.68075879 | 71.1128188 | 79.8967888 | -0.31586833 |
| homeostatic | 9dpa | 26.28960872 | 55.89446211 | 41.09203542 | 1.076875791 |
| homeostatic | 9dpa | 203.1742909 | 179.0470155 | 191.1106532 | -0.190354661 |
| homeostatic | 9dpa | 82.76389527 | 51.82030608 | 67.29210067 | -0.686938058 |
| homeostatic | 9dpa | 39.84797372 | 29.78669683 | 34.81733527 | -0.425666701 |
| homeostatic | 9dpa | 109.0421206 | 9.016195943 | 59.02915826 | -3.587832354 |
| homeostatic | 9dpa | 17.65191094 | 34.21064314 | 25.93127704 | 0.967987268 |
| homeostatic | 9dpa | 4.447022391 | 33.18195355 | 18.81448797 | 2.907396777 |
| homeostatic | 9dpa | 114.1612259 | 97.33764623 | 105.7494361 | -0.226785077 |
| homeostatic | 9dpa | 47.88624935 | 29.70327323 | 38.79476129 | -0.694334553 |
| homeostatic | 9dpa | 15.01495552 | 40.04367391 | 27.52931472 | 1.408433353 |
| homeostatic | 9dpa | 69.72666523 | 132.1914245 | 100.9590449 | 0.921693223 |
| homeostatic | 9dpa | 620.9608353 | 484.1473092 | 552.5540723 | -0.358308706 |
| homeostatic | 9dpa | 53.21512745 | 21.31717547 | 37.26615146 | -1.324884472 |
| homeostatic | 9dpa | 97.47602675 | 83.88606593 | 90.68104634 | -0.215682985 |
| homeostatic | 9dpa | 66.89772092 | 26.56091454 | 46.72931773 | -1.340276026 |
| homeostatic | 9dpa | 136.1092264 | 107.5989644 | 121.8540954 | -0.333934921 |
| homeostatic | 9dpa | 372.3587283 | 430.7039258 | 401.5313271 | 0.208433643 |
| homeostatic | 9dpa | 378.7425692 | 422.3811468 | 400.561858 | 0.15364351 |
| homeostatic | 9dpa | 341.5738346 | 222.6730453 | 282.1234399 | -0.618070174 |
| homeostatic | 9dpa | 99.76684187 | 176.4874366 | 138.1271393 | 0.824590066 |
| homeostatic | 9dpa | 100.1372393 | 70.1329012 | 85.13507023 | -0.512312509 |
| homeostatic | 9dpa | 168.5517819 | 205.9181097 | 187.2349458 | 0.288952545 |
| homeostatic | 9dpa | 973.6047176 | 1098.618354 | 1036.111536 | 0.17511302 |
| homeostatic | 9dpa | 7978.97502 | 9268.294019 | 8623.63452 | 0.216223005 |
| homeostatic | 9dpa | 141.7967344 | 44.78453173 | 93.29063307 | -1.661448356 |
| homeostatic | 9dpa | 34.09206177 | 22.36640881 | 28.22923529 | -0.606253118 |
| homeostatic | 9dpa | 45.65859621 | 22.94682337 | 34.30270979 | -0.999370783 |
| homeostatic | 9dpa | 771.2092788 | 650.6022095 | 710.9057442 | -0.247005021 |
| homeostatic | 9dpa | 43.47585441 | 16.487842 | 29.9818482 | -1.403799255 |
| homeostatic | 9dpa | 48.63010681 | 79.57897553 | 64.10454117 | 0.708221274 |
| homeostatic | 9dpa | 47.9298457 | 14.54216515 | 31.23600542 | -1.710526913 |
| homeostatic | 9dpa | 276.2576756 | 229.0780408 | 252.6678582 | -0.272591218 |
| homeostatic | 9dpa | 12.77930768 | 32.40696948 | 22.59313858 | 1.343351608 |
| homeostatic | 9dpa | 80.81996542 | 66.48841816 | 73.65419179 | -0.276797881 |
| homeostatic | 9dpa | 217.5018145 | 61.02853059 | 139.2651726 | -1.833153378 |
| homeostatic | 9dpa | 47.19632631 | 65.16785477 | 56.18209054 | 0.469386599 |
| homeostatic | 9dpa | 97.7724616 | 65.5071536 | 81.6398076 | -0.573996157 |
| homeostatic | 9dpa | 23.41414661 | 107.5119101 | 65.46302837 | 2.199614096 |
| homeostatic | 9dpa | 473.062296 | 520.9676521 | 497.014974 | 0.135914644 |
| homeostatic | 9dpa | 6.428483797 | 158.7980627 | 82.61327327 | 4.62710234 |
| homeostatic | 9dpa | 130.6305949 | 96.01747465 | 113.3240348 | -0.447118619 |
| homeostatic | 9dpa | 244.6966393 | 154.0414724 | 199.3690558 | -0.666971063 |

| | | | | | |
|---|---|---|---|---|---|
| homeostatic | 9dpa | 50.66251304 | 80.09422706 | 65.37837005 | 0.654582172 |
| homeostatic | 9dpa | 280.8113956 | 216.0635701 | 248.4374829 | -0.37627497 |
| homeostatic | 9dpa | 46.35932169 | 74.83580028 | 60.59756098 | 0.689971934 |
| homeostatic | 9dpa | 455.0226676 | 618.056227 | 536.5394473 | 0.441144633 |
| homeostatic | 9dpa | 968.2991893 | 708.3861866 | 838.3426879 | -0.450251416 |
| homeostatic | 9dpa | 83.37296314 | 7.012596844 | 45.19277999 | -3.560641458 |
| homeostatic | 9dpa | 479.7418913 | 551.5800662 | 515.6609787 | 0.203634999 |
| homeostatic | 9dpa | 88.83499249 | 12.52952653 | 50.68225951 | -2.83435726 |
| homeostatic | 9dpa | 293.5586788 | 376.1114209 | 334.8350498 | 0.35555928 |
| homeostatic | 9dpa | 229.6893662 | 188.7254877 | 209.2074269 | -0.277505846 |
| homeostatic | 9dpa | 35.34032239 | 22.6522278 | 28.9962751 | -0.651128598 |
| homeostatic | 9dpa | 73.9029493 | 40.95958597 | 57.43126764 | -0.852646793 |
| homeostatic | 9dpa | 120.862114 | 70.56074929 | 95.71143166 | -0.778043087 |
| homeostatic | 9dpa | 508.3826614 | 612.1868789 | 560.2847701 | 0.269953817 |
| homeostatic | 9dpa | 36.98171467 | 58.67983314 | 47.83077391 | 0.672527826 |
| homeostatic | 9dpa | 100.4455591 | 71.73369301 | 86.08962603 | -0.483647441 |
| homeostatic | 9dpa | 62.74403674 | 101.9684182 | 82.35622745 | 0.692901605 |
| homeostatic | 9dpa | 70.50260142 | 94.69335905 | 82.59798023 | 0.434202308 |
| homeostatic | 9dpa | 35.60453675 | 69.97502463 | 52.78978069 | 0.968313805 |
| homeostatic | 9dpa | 940.9982523 | 851.7217185 | 896.3599854 | -0.144849405 |
| homeostatic | 9dpa | 284.0957808 | 160.1963057 | 222.1460433 | -0.825698953 |
| homeostatic | 9dpa | 73.49979408 | 91.86582214 | 82.68280811 | 0.320858088 |
| homeostatic | 9dpa | 74.69356128 | 99.103061 | 86.89831114 | 0.412254794 |
| homeostatic | 9dpa | 409.2001552 | 338.8059792 | 374.0030672 | -0.275104793 |
| homeostatic | 9dpa | 113.4538552 | 147.2958359 | 130.3748455 | 0.379632925 |
| homeostatic | 9dpa | 62.02681795 | 48.03247516 | 55.02964656 | -0.382652731 |
| homeostatic | 9dpa | 42.14007749 | 26.31063184 | 34.22535467 | -0.689446926 |
| homeostatic | 9dpa | 84.98896561 | 100.9061271 | 92.94754636 | 0.243816145 |
| homeostatic | 9dpa | 74.4522399 | 43.20438312 | 58.82831151 | -0.78478051 |
| homeostatic | 9dpa | 38.24165259 | 50.44342595 | 44.34253927 | 0.390044879 |
| homeostatic | 9dpa | 28.65699909 | 46.4036777 | 37.53033839 | 0.689240576 |
| homeostatic | 9dpa | 395.0629635 | 327.5759613 | 361.3194624 | -0.274135635 |
| homeostatic | 9dpa | 32.10663701 | 24.05757559 | 28.0821063 | -0.424608346 |
| homeostatic | 9dpa | 54.09155519 | 42.77664354 | 48.43409937 | -0.342328981 |
| homeostatic | 9dpa | 66.56507306 | 198.3194056 | 132.4422393 | 1.574546203 |
| homeostatic | 9dpa | 34.25747346 | 95.48315279 | 64.87031312 | 1.477349597 |
| homeostatic | 9dpa | 34.25747346 | 95.48315279 | 64.87031312 | 1.477349597 |
| homeostatic | 9dpa | 34.25747346 | 95.48315279 | 64.87031312 | 1.477349597 |
| homeostatic | 9dpa | 237.0194648 | 207.1763837 | 222.0979242 | -0.187893235 |
| homeostatic | 9dpa | 180.8063224 | 145.3273465 | 163.0668344 | -0.308790345 |
| homeostatic | 9dpa | 21.78404072 | 42.26876973 | 32.02640522 | 0.957495097 |
| homeostatic | 9dpa | 64.01120773 | 99.29487185 | 81.65303979 | 0.632598407 |
| homeostatic | 9dpa | 72.51363277 | 45.81990345 | 59.16676811 | -0.658091267 |
| homeostatic | 9dpa | 141.9790796 | 120.0287538 | 131.0039167 | -0.241973055 |
| homeostatic | 9dpa | 42.96270233 | 14.77970403 | 28.87120318 | -1.545549946 |

| | | | | | |
|---|---|---|---|---|---|
| homeostatic | 9dpa | 58.17504736 | 36.15052572 | 47.16278654 | -0.68757945 |
| homeostatic | 9dpa | 388.038691 | 204.1401512 | 296.0894211 | -0.928610033 |
| homeostatic | 9dpa | 320.3152698 | 257.5136842 | 288.914477 | -0.314979274 |
| homeostatic | 9dpa | 240.066548 | 280.4861796 | 260.2763638 | 0.223051836 |
| homeostatic | 9dpa | 80.30872445 | 11.2933598 | 45.80104213 | -2.822989553 |
| homeostatic | 9dpa | 72.84595751 | 53.7145833 | 63.28027041 | -0.43996845 |
| homeostatic | 9dpa | 1155.846922 | 1288.326176 | 1222.086549 | 0.156569027 |
| homeostatic | 9dpa | 384.3502444 | 120.9733912 | 252.6618178 | -1.668531233 |
| homeostatic | 9dpa | 111.9262233 | 81.42109366 | 96.67365847 | -0.458983472 |
| homeostatic | 9dpa | 360.9662068 | 427.6729293 | 394.319568 | 0.243115182 |
| homeostatic | 9dpa | 462.3769565 | 519.4049809 | 490.8909687 | 0.17049565 |
| homeostatic | 9dpa | 37.5110694 | 22.48186545 | 29.99646743 | -0.747754855 |
| homeostatic | 9dpa | 61.39552871 | 33.01616601 | 47.20584736 | -0.903987682 |
| homeostatic | 9dpa | 201.9762229 | 139.8543876 | 170.9153052 | -0.528491592 |
| homeostatic | 9dpa | 124.2292091 | 85.66742435 | 104.9483167 | -0.542015243 |
| homeostatic | 9dpa | 2100.098586 | 2271.499634 | 2185.79911 | 0.114350917 |
| homeostatic | 9dpa | 54.20682219 | 76.96819946 | 65.58751083 | 0.496349298 |
| homeostatic | 9dpa | 351.0892023 | 384.9834894 | 368.0363459 | 0.129824628 |
| homeostatic | 9dpa | 42.79851954 | 25.49774533 | 34.14813243 | -0.746051511 |
| homeostatic | 9dpa | 4.157299939 | 26.8597826 | 15.50854127 | 2.691852324 |
| homeostatic | 9dpa | 379.461105 | 287.0152047 | 333.2381549 | -0.406495712 |
| homeostatic | 9dpa | 4565.474669 | 5080.666713 | 4823.070691 | 0.153969783 |
| homeostatic | 9dpa | 83.50887438 | 139.8699715 | 111.689423 | 0.745568013 |
| homeostatic | 9dpa | 1038.462143 | 1195.759256 | 1117.110699 | 0.205656847 |
| homeostatic | 9dpa | 34.93917743 | 61.73853835 | 48.33885789 | 0.823855706 |
| homeostatic | 9dpa | 436.2205972 | 373.2058912 | 404.7132442 | -0.229797381 |
| homeostatic | 9dpa | 126.5832731 | 67.35810408 | 96.97068859 | -0.913698987 |
| homeostatic | 9dpa | 254.9193907 | 223.8937189 | 239.4065548 | -0.192559721 |
| homeostatic | 9dpa | 44.54270474 | 18.66334546 | 31.6030251 | -1.250323125 |
| homeostatic | 9dpa | 1851.841213 | 2002.418939 | 1927.130076 | 0.112197704 |
| homeostatic | 9dpa | 67.98387352 | 28.28519027 | 48.13453189 | -1.27190222 |
| homeostatic | 9dpa | 84.31300865 | 50.97217622 | 67.64259243 | -0.723933526 |
| homeostatic | 9dpa | 1187.337304 | 993.6900864 | 1090.513695 | -0.255250367 |
| homeostatic | 9dpa | 457.9562921 | 418.1236354 | 438.0399637 | -0.129947191 |
| homeostatic | 9dpa | 2966.639458 | 3216.108277 | 3091.373867 | 0.116875026 |
| homeostatic | 9dpa | 53.18381342 | 42.34442225 | 47.76411783 | -0.326577779 |
| homeostatic | 9dpa | 142.9534431 | 185.9635753 | 164.4585092 | 0.377257722 |
| homeostatic | 9dpa | 42.00177198 | 24.5863424 | 33.29405719 | -0.751507203 |
| homeostatic | 9dpa | 165.5112874 | 184.4450246 | 174.978156 | 0.157833435 |
| homeostatic | 9dpa | 64.07446096 | 191.3360997 | 127.7052803 | 1.578688854 |
| homeostatic | 9dpa | 45.29800637 | 34.08106011 | 39.68953324 | -0.418970707 |
| homeostatic | 9dpa | 41.54503097 | 23.47156804 | 32.50829951 | -0.822278742 |
| homeostatic | 9dpa | 69.04373147 | 85.72776395 | 77.38574771 | 0.317015242 |
| homeostatic | 9dpa | 44.75371228 | 10.17583231 | 27.46477229 | -2.136830379 |
| homeostatic | 9dpa | 1000.039943 | 1187.855762 | 1093.947853 | 0.249354534 |

| | | | | | |
|---|---|---|---|---|---|
| homeostatic | 9dpa | 34.8157756 | 18.63095087 | 26.72336323 | -0.88785279 |
| homeostatic | 9dpa | 1382.458019 | 1542.692061 | 1462.57504 | 0.15974479 |
| homeostatic | 9dpa | 41.69839094 | 22.72954212 | 32.21396653 | -0.877207945 |
| homeostatic | 9dpa | 45.72776024 | 36.18585167 | 40.95680595 | -0.348871858 |
| homeostatic | 9dpa | 66.12023495 | 104.2537266 | 85.18698076 | 0.65388959 |
| homeostatic | 9dpa | 693.6498698 | 828.553535 | 761.1017024 | 0.258167063 |
| homeostatic | 9dpa | 364.3263195 | 404.5076245 | 384.416972 | 0.144230012 |
| homeostatic | 9dpa | 297.1635078 | 232.6755987 | 264.9195532 | -0.355906021 |
| homeostatic | 9dpa | 41.0894447 | 57.62660737 | 49.35802603 | 0.482627683 |
| homeostatic | 9dpa | 64.77624357 | 17.95615196 | 41.36619776 | -1.851911282 |
| homeostatic | 9dpa | 64.77624357 | 17.95615196 | 41.36619776 | -1.851911282 |
| homeostatic | 9dpa | 64.77624357 | 17.95615196 | 41.36619776 | -1.851911282 |
| homeostatic | 9dpa | 64.77624357 | 17.95615196 | 41.36619776 | -1.851911282 |
| homeostatic | 9dpa | 527.740486 | 839.4305159 | 683.5855009 | 0.67038447 |
| homeostatic | 9dpa | 209.9606554 | 123.5784991 | 166.7695772 | -0.768332331 |
| homeostatic | 9dpa | 103.935939 | 83.17540776 | 93.5556734 | -0.317480786 |
| homeostatic | 9dpa | 26.12371639 | 2.12617304 | 14.12494471 | -3.617935489 |
| homeostatic | 9dpa | 26.12371639 | 2.12617304 | 14.12494471 | -3.617935489 |
| homeostatic | 9dpa | 26.12371639 | 2.12617304 | 14.12494471 | -3.617935489 |
| homeostatic | 9dpa | 26.12371639 | 2.12617304 | 14.12494471 | -3.617935489 |
| homeostatic | 9dpa | 64.57742669 | 47.54436969 | 56.06089819 | -0.4383934 |
| homeostatic | 9dpa | 2488.264266 | 1761.882195 | 2125.073231 | -0.498428714 |
| homeostatic | 9dpa | 39.52432542 | 50.78423072 | 45.15427807 | 0.367662736 |
| homeostatic | 9dpa | 545.5043017 | 600.7626509 | 573.1334763 | 0.139541457 |
| homeostatic | 9dpa | 83.013267 | 59.75539109 | 71.38432905 | -0.471744759 |
| homeostatic | 9dpa | 157.0788073 | 122.9235112 | 140.0011592 | -0.346819408 |
| homeostatic | 9dpa | 88.30123763 | 52.52847041 | 70.41485402 | -0.749784305 |
| homeostatic | 9dpa | 530.7285557 | 616.3740859 | 573.5513208 | 0.214227358 |
| homeostatic | 9dpa | 21.63867481 | 31.89058535 | 26.76463008 | 0.545572948 |
| homeostatic | 9dpa | 85474.77476 | 71691.43947 | 78583.10712 | -0.253700548 |
| homeostatic | 9dpa | 73.84196996 | 57.67263836 | 65.75730416 | -0.348798138 |
| homeostatic | 9dpa | 49.87204194 | 20.11369417 | 34.99286805 | -1.318275907 |
| homeostatic | 9dpa | 32.49721171 | 18.54698931 | 25.52210051 | -0.819825056 |
| homeostatic | 9dpa | 97.69856846 | 78.57577742 | 88.13717294 | -0.320962556 |
| homeostatic | 9dpa | 100.4278321 | 76.50585223 | 88.46684215 | -0.398140526 |
| homeostatic | 9dpa | 559.8832584 | 810.890272 | 685.3867652 | 0.534496939 |
| homeostatic | 9dpa | 55.41149653 | 31.77479062 | 43.59314358 | -0.796852282 |
| homeostatic | 9dpa | 42800.81462 | 37239.22256 | 40020.01859 | -0.200778229 |
| homeostatic | 9dpa | 228.2126837 | 205.0515791 | 216.6321314 | -0.159048974 |
| homeostatic | 9dpa | 588.8024219 | 497.8863964 | 543.3444091 | -0.241215921 |
| homeostatic | 9dpa | 188.4084493 | 214.5636866 | 201.4860679 | 0.18475594 |
| homeostatic | 9dpa | 105.7283095 | 71.61940182 | 88.67385565 | -0.563054024 |
| homeostatic | 9dpa | 24.36009603 | 50.97359162 | 37.66684382 | 1.070172253 |
| homeostatic | 9dpa | 743.2574686 | 676.8638239 | 710.0606463 | -0.129853953 |
| homeostatic | 9dpa | 170.4374826 | 129.9797925 | 150.2086376 | -0.389423361 |

| | | | | | |
|---|---|---|---|---|---|
| homeostatic | 9dpa | 507.808546 | 556.7235886 | 532.2660673 | 0.138052352 |
| homeostatic | 9dpa | 7093.311903 | 7687.154335 | 7390.233119 | 0.115977344 |
| homeostatic | 9dpa | 500.3673455 | 669.8742385 | 585.120792 | 0.421591589 |
| homeostatic | 9dpa | 344.1075705 | 382.1254591 | 363.1165148 | 0.150627943 |
| homeostatic | 9dpa | 33.06842047 | 22.77504745 | 27.92173396 | -0.562833161 |
| homeostatic | 9dpa | 100.6394344 | 128.486215 | 114.5628247 | 0.344176217 |
| homeostatic | 9dpa | 8.117970295 | 93.00271274 | 50.56034152 | 3.513428481 |
| homeostatic | 9dpa | 95.94062069 | 121.4438523 | 108.6922365 | 0.34393588 |
| homeostatic | 9dpa | 59.71463359 | 47.98804715 | 53.85134037 | -0.319961732 |
| homeostatic | 9dpa | 189.3547261 | 41.17285077 | 115.2637884 | -2.201728213 |
| homeostatic | 9dpa | 82.74425041 | 64.09288243 | 73.41856642 | -0.365608813 |
| homeostatic | 9dpa | 131.190948 | 103.5303605 | 117.3606543 | -0.336344034 |
| homeostatic | 9dpa | 188.5428684 | 246.1266698 | 217.3347691 | 0.387099135 |
| homeostatic | 9dpa | 50.97889702 | 17.05298325 | 34.01594013 | -1.570014213 |
| homeostatic | 9dpa | 48.5174289 | 69.21856535 | 58.86799712 | 0.50781635 |
| homeostatic | 9dpa | 539.1860926 | 612.6483939 | 575.9172432 | 0.18325725 |
| homeostatic | 9dpa | 22.68784957 | 38.7006619 | 30.69425574 | 0.773086153 |
| homeostatic | 9dpa | 25.42314127 | 70.93344929 | 48.17829528 | 1.482914834 |
| homeostatic | 9dpa | 247.1909485 | 208.1537895 | 227.672369 | -0.248112534 |
| homeostatic | 9dpa | 174.6172728 | 142.700036 | 158.6586544 | -0.296023999 |
| homeostatic | 9dpa | 92.04882465 | 190.4990904 | 141.2739575 | 1.049627034 |
| homeostatic | 9dpa | 314.7219787 | 655.1189404 | 484.9204595 | 1.058014062 |
| homeostatic | 9dpa | 118.7715747 | 40.62498869 | 79.6982817 | -1.552657259 |
| homeostatic | 9dpa | 162.6269878 | 101.7591203 | 132.193054 | -0.672766402 |
| homeostatic | 9dpa | 43.90709722 | 102.8666804 | 73.38688881 | 1.228347773 |
| homeostatic | 9dpa | 23.67360932 | 5.30112549 | 14.4873674 | -2.147982408 |
| homeostatic | 9dpa | 78.98488452 | 55.04890899 | 67.01689676 | -0.522146551 |
| homeostatic | 9dpa | 15.95481888 | 71.67748252 | 43.8161507 | 2.168122862 |
| homeostatic | 9dpa | 64.19594996 | 15.42810902 | 39.81202949 | -2.048109502 |
| homeostatic | 9dpa | 412.2175947 | 344.5792111 | 378.3984029 | -0.257165418 |
| homeostatic | 9dpa | 591.4746085 | 360.9834004 | 476.2290045 | -0.712098176 |
| homeostatic | 9dpa | 43.26381095 | 26.96193653 | 35.11287374 | -0.69495132 |
| homeostatic | 9dpa | 311.9032766 | 272.8930273 | 292.3981519 | -0.19358358 |
| homeostatic | 9dpa | 85.78490025 | 59.78875763 | 72.78682894 | -0.522423293 |
| homeostatic | 9dpa | 224.3164739 | 283.610163 | 253.9633184 | 0.337205824 |
| homeostatic | 9dpa | 70.52882958 | 39.36862276 | 54.94872617 | -0.843569157 |
| homeostatic | 9dpa | 157.256019 | 138.7499068 | 148.0029629 | -0.188427221 |
| homeostatic | 9dpa | 9028.647941 | 9987.934484 | 9508.291212 | 0.146020369 |
| homeostatic | 9dpa | 86.22980407 | 116.130579 | 101.1801915 | 0.421621574 |
| homeostatic | 9dpa | 299.7634648 | 223.1260949 | 261.4447798 | -0.428928913 |
| homeostatic | 9dpa | 84.9940854 | 27.94732196 | 56.47070368 | -1.605576085 |
| homeostatic | 9dpa | 43.56449893 | 31.94027039 | 37.75238466 | -0.440665881 |
| homeostatic | 9dpa | 38.10203417 | 18.54878791 | 28.32541104 | -1.017789091 |
| homeostatic | 9dpa | 31.93795948 | 16.65281988 | 24.29538968 | -0.938190166 |
| homeostatic | 9dpa | 234.6554635 | 154.1879158 | 194.4216897 | -0.604763925 |

| | | | | | |
|---|---|---|---|---|---|
| homeostatic | 9dpa | 10.37296204 | 117.660555 | 64.01675852 | 3.500428371 |
| homeostatic | 9dpa | 66.06080997 | 42.34966598 | 54.20523797 | -0.643536059 |
| homeostatic | 9dpa | 557.4767088 | 343.0218847 | 450.2492967 | -0.700985302 |
| homeostatic | 9dpa | 83.61541877 | 100.5509958 | 92.08320727 | 0.27251398 |
| homeostatic | 9dpa | 233.4628809 | 181.3605749 | 207.4117279 | -0.36473353 |
| homeostatic | 9dpa | 116.0917959 | 166.5458865 | 141.3188412 | 0.519102994 |
| homeostatic | 9dpa | 401.3972534 | 277.4523816 | 339.4248175 | -0.534344807 |
| homeostatic | 9dpa | 5378.578147 | 5795.391591 | 5586.984869 | 0.107058177 |
| homeostatic | 9dpa | 35.92277639 | 17.05993421 | 26.4913553 | -1.077646441 |
| homeostatic | 9dpa | 1067.968404 | 1207.651302 | 1137.809853 | 0.178015703 |
| homeostatic | 9dpa | 40.99254108 | 26.87175718 | 33.93214913 | -0.613799005 |
| homeostatic | 9dpa | 88.19974167 | 51.26183442 | 69.73078804 | -0.778927216 |
| homeostatic | 9dpa | 59.17845049 | 77.78362593 | 68.48103821 | 0.401070779 |
| homeostatic | 9dpa | 557.7976846 | 314.8603362 | 436.3290104 | -0.8249574 |
| homeostatic | 9dpa | 37.55593299 | 60.79235679 | 49.17414489 | 0.689097933 |
| homeostatic | 9dpa | 3.156988448 | 36.5595518 | 19.85827012 | 3.523305333 |
| homeostatic | 9dpa | 47.18632423 | 17.10309874 | 32.14471149 | -1.45109816 |
| homeostatic | 9dpa | 105.9506034 | 128.1846631 | 117.0676332 | 0.285248706 |
| homeostatic | 9dpa | 306.6625626 | 191.0893001 | 248.8759313 | -0.683880487 |
| homeostatic | 9dpa | 87.49972918 | 154.3582486 | 120.9289889 | 0.820551959 |
| homeostatic | 9dpa | 116.1466883 | 148.321293 | 132.2339907 | 0.357611386 |
| homeostatic | 9dpa | 220.2384672 | 193.5317228 | 206.885095 | -0.196893354 |
| homeostatic | 9dpa | 1093.863576 | 987.3715808 | 1040.617579 | -0.148578594 |
| homeostatic | 9dpa | 66.77448828 | 92.53116878 | 79.65282853 | 0.468200241 |
| homeostatic | 9dpa | 32.48745931 | 11.12266261 | 21.80506096 | -1.55370458 |
| homeostatic | 9dpa | 70.18353068 | 33.75578948 | 51.96966008 | -1.0626662 |
| homeostatic | 9dpa | 31.1185127 | 21.22981856 | 26.17416563 | -0.559795001 |
| homeostatic | 9dpa | 350.4183402 | 210.969628 | 280.6939841 | -0.731664129 |
| homeostatic | 9dpa | 25.00831976 | 40.09836532 | 32.55334254 | 0.671203549 |
| homeostatic | 9dpa | 146.9923096 | 178.419886 | 162.7060978 | 0.275429186 |
| homeostatic | 9dpa | 1168.307225 | 1367.403971 | 1267.855598 | 0.22790675 |
| homeostatic | 9dpa | 12172.85979 | 3830.710699 | 8001.785242 | -1.668016683 |
| homeostatic | 9dpa | 210.3935117 | 231.7407453 | 221.0671285 | 0.137908598 |
| homeostatic | 9dpa | 143.1868792 | 121.8166166 | 132.5017479 | -0.242857016 |
| homeostatic | 9dpa | 85.03264846 | 53.65108319 | 69.34186583 | -0.664223474 |
| homeostatic | 9dpa | 106.6969452 | 24.09020077 | 65.39357296 | -2.151562441 |
| homeostatic | 9dpa | 398.5815235 | 228.139241 | 313.3603822 | -0.803448294 |
| homeostatic | 9dpa | 240.1984515 | 278.4789064 | 259.338679 | 0.208543215 |
| homeostatic | 9dpa | 1.871327966 | 26.78638464 | 14.3288563 | 3.841530161 |
| homeostatic | 9dpa | 120.6372335 | 98.47519794 | 109.5562157 | -0.29312013 |
| homeostatic | 9dpa | 578.7200418 | 701.9579865 | 640.3390142 | 0.280501837 |
| homeostatic | 9dpa | 48.37128146 | 65.34980172 | 56.86054159 | 0.436319159 |
| homeostatic | 9dpa | 344.9186321 | 312.7641871 | 328.8414096 | -0.149237692 |
| homeostatic | 9dpa | 27.41656838 | 15.890641 | 21.65360469 | -0.805348719 |
| homeostatic | 9dpa | 122.6762645 | 10.1583823 | 66.4173234 | -3.593833316 |

| | | | | | |
|---|---|---|---|---|---|
| homeostatic | 9dpa | 180.8520779 | 273.8847185 | 227.3683982 | 0.597501485 |
| homeostatic | 9dpa | 248.2392741 | 362.8219214 | 305.5305977 | 0.548007061 |
| homeostatic | 9dpa | 1061.668368 | 954.1146067 | 1007.891487 | -0.153921535 |
| homeostatic | 9dpa | 3065.199418 | 3459.112277 | 3262.155847 | 0.174204487 |
| homeostatic | 9dpa | 33.85663269 | 15.13890616 | 24.49776942 | -1.159883572 |
| homeostatic | 9dpa | 45.05864967 | 23.79963411 | 34.42914189 | -0.906825441 |
| homeostatic | 9dpa | 86.54355795 | 14.97645012 | 50.76000404 | -2.532648962 |
| homeostatic | 9dpa | 25.2828126 | 41.63935889 | 33.46108574 | 0.7282015 |
| homeostatic | 9dpa | 70.76426554 | 127.5299131 | 99.14708934 | 0.850150483 |
| homeostatic | 9dpa | 64.49915197 | 49.57318908 | 57.03617053 | -0.383637999 |
| homeostatic | 9dpa | 45.67379208 | 141.4599691 | 93.56688057 | 1.630192744 |
| homeostatic | 9dpa | 49.51605652 | 73.42622552 | 61.47114102 | 0.570567786 |
| homeostatic | 9dpa | 41.91731954 | 32.74548071 | 37.33140013 | -0.371197034 |
| homeostatic | 9dpa | 43.3492601 | 26.64978244 | 34.99952127 | -0.683007508 |
| homeostatic | 9dpa | 56.64020136 | 103.1624118 | 79.9013066 | 0.865225082 |
| homeostatic | 9dpa | 74.00999424 | 10.55920482 | 42.28459953 | -2.801793975 |
| homeostatic | 9dpa | 20.22384535 | 34.30525949 | 27.26455242 | 0.763070453 |
| homeostatic | 9dpa | 20.06815321 | 34.08112107 | 27.07463714 | 0.768311809 |
| homeostatic | 9dpa | 4428.517336 | 5079.107292 | 4753.812314 | 0.197417971 |
| homeostatic | 9dpa | 12.28541414 | 52.78994474 | 32.53767944 | 2.101395787 |
| homeostatic | 9dpa | 166.4990599 | 221.7782102 | 194.1386351 | 0.412879381 |
| homeostatic | 9dpa | 37.59674922 | 23.32846123 | 30.46260522 | -0.694212114 |
| homeostatic | 9dpa | 120.0602764 | 192.2596078 | 156.1599421 | 0.678102062 |
| homeostatic | 9dpa | 20.49743828 | 36.89072815 | 28.69408321 | 0.839770016 |
| homeostatic | 9dpa | 47.84726847 | 32.35112067 | 40.09919457 | -0.57063031 |
| homeostatic | 9dpa | 661.8027499 | 763.123571 | 712.4631605 | 0.204059289 |
| homeostatic | 9dpa | 207.5520322 | 242.5406398 | 225.046336 | 0.227931499 |
| homeostatic | 9dpa | 1063.514488 | 1240.811446 | 1152.162967 | 0.223367105 |
| homeostatic | 9dpa | 85.5630448 | 34.9443709 | 60.25370785 | -1.290794633 |
| homeostatic | 9dpa | 233.5406465 | 206.039722 | 219.7901843 | -0.178650051 |
| homeostatic | 9dpa | 251.6447164 | 375.5556003 | 313.6001584 | 0.576844798 |
| homeostatic | 9dpa | 951.2937762 | 1125.559558 | 1038.426667 | 0.242774137 |
| homeostatic | 9dpa | 268.7681323 | 236.0142313 | 252.3911818 | -0.192402709 |
| homeostatic | 9dpa | 176.1788415 | 153.2597448 | 164.7192931 | -0.193576537 |
| homeostatic | 9dpa | 72.01284643 | 58.63026749 | 65.32155696 | -0.304983806 |
| homeostatic | 9dpa | 100.6318909 | 119.2219091 | 109.9269 | 0.245134821 |
| homeostatic | 9dpa | 199.1869928 | 168.9897766 | 184.0883847 | -0.232069549 |
| homeostatic | 9dpa | 152.0200448 | 73.43860809 | 112.7293265 | -1.047801665 |
| homeostatic | 9dpa | 14.74532637 | 103.0584247 | 58.90187551 | 2.806716552 |
| homeostatic | 9dpa | 168.6576516 | 96.93713391 | 132.7973927 | -0.800096732 |
| homeostatic | 9dpa | 147.8552206 | 95.02490278 | 121.4400617 | -0.643469067 |
| homeostatic | 9dpa | 59.21627817 | 44.14475828 | 51.68051822 | -0.42002875 |
| homeostatic | 9dpa | 202.3891924 | 250.7611323 | 226.5751623 | 0.304486049 |
| homeostatic | 9dpa | 213.0940494 | 303.5882487 | 258.341149 | 0.50981825 |
| homeostatic | 9dpa | 77.78544513 | 62.18204847 | 69.9837468 | -0.315824739 |

| | | | | | |
|---|---|---|---|---|---|
| homeostatic | 9dpa | 75.93493006 | 89.16336306 | 82.54914656 | 0.230630885 |
| homeostatic | 9dpa | 248.8378298 | 340.8883156 | 294.8630727 | 0.453734828 |
| homeostatic | 9dpa | 13.35667361 | 26.00729182 | 19.68198272 | 0.960725212 |
| homeostatic | 9dpa | 326.0345872 | 293.1868105 | 309.6106989 | -0.152052053 |
| homeostatic | 9dpa | 289.7074118 | 245.0690016 | 267.3882067 | -0.239966006 |
| homeostatic | 9dpa | 192.1995252 | 265.6862541 | 228.9428897 | 0.469912519 |
| homeostatic | 9dpa | 103.2691869 | 155.3888121 | 129.3289995 | 0.588069482 |
| homeostatic | 9dpa | 3330.267523 | 2812.839646 | 3071.553584 | -0.24309514 |
| homeostatic | 9dpa | 176.3018015 | 92.14642386 | 134.2241127 | -0.935346078 |
| homeostatic | 9dpa | 320.9250934 | 364.3986005 | 342.6618469 | 0.182109223 |
| homeostatic | 9dpa | 116.7343523 | 42.90253558 | 79.81844394 | -1.442795245 |
| homeostatic | 9dpa | 89.64660163 | 129.8642788 | 109.7554402 | 0.537831441 |
| homeostatic | 9dpa | 50.42262673 | 18.37987987 | 34.4012533 | -1.464175395 |
| homeostatic | 9dpa | 150.6504067 | 81.10874143 | 115.8795741 | -0.893699439 |
| homeostatic | 9dpa | 16.14680867 | 33.28369332 | 24.71525099 | 1.03113849 |
| homeostatic | 9dpa | 149.8085427 | 105.4590027 | 127.6337727 | -0.498996726 |
| homeostatic | 9dpa | 339.4727563 | 183.465769 | 261.4692627 | -0.889445141 |
| homeostatic | 9dpa | 21.75012865 | 60.15807378 | 40.95410121 | 1.471145541 |
| homeostatic | 9dpa | 37.00869045 | 19.25074053 | 28.12971549 | -0.949336969 |
| homeostatic | 9dpa | 70.31145969 | 58.91778365 | 64.61462167 | -0.26186663 |
| homeostatic | 9dpa | 49.90709714 | 26.27177375 | 38.08943545 | -0.914736597 |
| homeostatic | 9dpa | 185.9151464 | 131.7881327 | 158.8516395 | -0.494492166 |
| homeostatic | 9dpa | 293.3100951 | 464.1351899 | 378.7226425 | 0.663220325 |
| homeostatic | 9dpa | 105.0535827 | 75.58236848 | 90.31797559 | -0.474094709 |
| homeostatic | 9dpa | 193.963431 | 110.1649392 | 152.0641851 | -0.818345237 |
| homeostatic | 9dpa | 39.92144339 | 70.7100698 | 55.3157566 | 0.827117381 |
| homeostatic | 9dpa | 58.69676321 | 86.9770147 | 72.83688895 | 0.557962456 |
| homeostatic | 9dpa | 45.43314913 | 33.65409372 | 39.54362143 | -0.413276238 |
| homeostatic | 9dpa | 218.9427937 | 180.555801 | 199.7492973 | -0.282437031 |
| homeostatic | 9dpa | 438.1293827 | 178.7159116 | 308.4226471 | -1.293128731 |
| homeostatic | 9dpa | 1672.920779 | 1371.999284 | 1522.460031 | -0.286387978 |
| homeostatic | 9dpa | 81.42067075 | 59.71554695 | 70.56810885 | -0.462192742 |
| homeostatic | 9dpa | 49.07922995 | 19.9390395 | 34.50913473 | -1.292694468 |
| homeostatic | 9dpa | 92.82000278 | 54.61488161 | 73.7174422 | -0.765089103 |
| homeostatic | 9dpa | 86.60833212 | 37.43703512 | 62.02268362 | -1.211773121 |
| homeostatic | 9dpa | 81.93355408 | 48.35820397 | 65.14587902 | -0.754050631 |
| homeostatic | 9dpa | 50.08048387 | 28.44931529 | 39.26489958 | -0.826301384 |
| homeostatic | 9dpa | 18.13648279 | 33.32900784 | 25.73274531 | 0.873909217 |
| homeostatic | 9dpa | 328.1239507 | 113.6826593 | 220.903305 | -1.529577129 |
| homeostatic | 9dpa | 398.7591783 | 331.9407196 | 365.349949 | -0.268577191 |
| homeostatic | 9dpa | 444.0442974 | 353.4355917 | 398.7399445 | -0.325998096 |
| homeostatic | 9dpa | 163.1161226 | 108.2200959 | 135.6681092 | -0.584900784 |
| homeostatic | 9dpa | 46.85828863 | 28.45790317 | 37.6580959 | -0.723599967 |
| homeostatic | 9dpa | 1189.167462 | 897.9896713 | 1043.578567 | -0.406102241 |
| homeostatic | 9dpa | 90.25011454 | 105.0204968 | 97.63530566 | 0.221104433 |

| | | | | | |
|---|---|---|---|---|---|
| homeostatic | 9dpa | 22451.69533 | 26534.32378 | 24493.00956 | 0.24106267 |
| homeostatic | 9dpa | 52.45508877 | 40.42051474 | 46.43780176 | -0.371677752 |
| homeostatic | 9dpa | 177.13983 | 144.622838 | 160.881334 | -0.295882986 |
| homeostatic | 9dpa | 12.09434335 | 57.03158377 | 34.56296356 | 2.239968723 |
| homeostatic | 9dpa | 3085.414294 | 3906.584159 | 3495.999227 | 0.340555253 |
| homeostatic | 9dpa | 71.22257868 | 111.1254115 | 91.17399511 | 0.633799477 |
| homeostatic | 9dpa | 115.2911036 | 77.40757412 | 96.34933887 | -0.574327043 |
| homeostatic | 9dpa | 14.83859273 | 29.39984225 | 22.11921749 | 0.981378453 |
| homeostatic | 9dpa | 289.7991387 | 231.2301335 | 260.5146361 | -0.322663193 |
| homeostatic | 9dpa | 127.4911168 | 92.87782666 | 110.1844717 | -0.454693965 |
| homeostatic | 9dpa | 41.20231695 | 54.84226711 | 48.02229203 | 0.429185842 |
| homeostatic | 9dpa | 80.27541206 | 44.82938549 | 62.55239877 | -0.843534715 |
| homeostatic | 9dpa | 10.58557651 | 31.85836967 | 21.22197309 | 1.587461627 |
| homeostatic | 9dpa | 3.607986798 | 41.61782336 | 22.61290508 | 3.519616093 |
| homeostatic | 9dpa | 21.50122966 | 100.2173077 | 60.85926869 | 2.217104556 |
| homeostatic | 9dpa | 429.3987349 | 380.2614818 | 404.8301084 | -0.179810595 |
| homeostatic | 9dpa | 94.29620355 | 128.1722594 | 111.2342315 | 0.447639751 |
| homeostatic | 9dpa | 522.8057499 | 667.6389756 | 595.2223627 | 0.351299307 |
| homeostatic | 9dpa | 169.973742 | 228.1270742 | 199.0504081 | 0.424250834 |
| homeostatic | 9dpa | 158.1372654 | 105.2553321 | 131.6962987 | -0.588022336 |
| homeostatic | 9dpa | 347.1372284 | 380.2015167 | 363.6693725 | 0.136406388 |
| homeostatic | 9dpa | 107.3308397 | 141.3680673 | 124.3494535 | 0.402520798 |
| homeostatic | 9dpa | 1157.728816 | 1248.759472 | 1203.244144 | 0.108769235 |
| homeostatic | 9dpa | 126.1073429 | 145.1503139 | 135.6288284 | 0.208445941 |
| homeostatic | 9dpa | 456.8429351 | 396.868828 | 426.8558816 | -0.198080221 |
| homeostatic | 9dpa | 16.9445378 | 35.49346282 | 26.21900031 | 1.063112034 |
| homeostatic | 9dpa | 23.50274386 | 34.16099741 | 28.83187063 | 0.530144737 |
| homeostatic | 9dpa | 2499.961502 | 2793.367479 | 2646.664491 | 0.160664454 |
| homeostatic | 9dpa | 52.04259791 | 13.28098313 | 32.66179052 | -1.959621862 |
| homeostatic | 9dpa | 6.313976896 | 40.78669667 | 23.55033678 | 2.681475247 |
| homeostatic | 9dpa | 54.62235936 | 19.72187733 | 37.17211835 | -1.469193226 |
| homeostatic | 9dpa | 67.41131924 | 47.67341619 | 57.54236772 | -0.504315479 |
| homeostatic | 9dpa | 372.9942162 | 298.4834655 | 335.7388408 | -0.321358057 |
| homeostatic | 9dpa | 107.1268986 | 37.85987962 | 72.49338911 | -1.501834636 |
| homeostatic | 9dpa | 225.7970492 | 180.5919728 | 203.194511 | -0.320853735 |
| homeostatic | 9dpa | 31.14769502 | 59.02676986 | 45.08723244 | 0.916913585 |
| homeostatic | 9dpa | 101.2664092 | 66.61075263 | 83.93858091 | -0.609325106 |
| homeostatic | 9dpa | 110.5503957 | 95.06219143 | 102.8062936 | -0.224340604 |
| homeostatic | 9dpa | 6722.282104 | 7481.483869 | 7101.882986 | 0.154737693 |
| homeostatic | 9dpa | 208.4002303 | 274.0132297 | 241.20673 | 0.393499634 |
| homeostatic | 9dpa | 67.39213071 | 116.4765391 | 91.9343349 | 0.793534513 |
| homeostatic | 9dpa | 59.6181565 | 126.0253343 | 92.82174539 | 1.082031719 |
| homeostatic | 9dpa | 33.22483921 | 9.465986226 | 21.34541272 | -1.817325498 |
| homeostatic | 9dpa | 42.93090336 | 83.14337556 | 63.03713946 | 0.9529085 |
| homeostatic | 9dpa | 16.34281803 | 31.4385383 | 23.89067816 | 0.934520268 |

| | | | | | |
|---|---|---|---|---|---|
| homeostatic | 9dpa | 15.95187673 | 27.20461517 | 21.57824595 | 0.775938736 |
| homeostatic | 9dpa | 20.09629243 | 33.37475775 | 26.73552509 | 0.737162749 |
| homeostatic | 9dpa | 9476.474739 | 8659.551311 | 9068.013025 | -0.129841978 |
| homeostatic | 9dpa | 136.7549415 | 11.16759675 | 73.96126913 | -3.615415151 |
| homeostatic | 9dpa | 1142.546663 | 1238.748475 | 1190.647569 | 0.117417472 |
| homeostatic | 9dpa | 132.8894359 | 478.294905 | 305.5921704 | 1.847523064 |
| homeostatic | 9dpa | 147.7906257 | 98.13942402 | 122.9650248 | -0.588347733 |
| homeostatic | 9dpa | 42.54083902 | 31.56211883 | 37.05147893 | -0.44183688 |
| homeostatic | 9dpa | 8419.834869 | 9943.961542 | 9181.898205 | 0.240194832 |
| homeostatic | 9dpa | 90.35194626 | 43.57877423 | 66.96536025 | -1.045547436 |
| homeostatic | 9dpa | 49.99529146 | 66.05091707 | 58.02310427 | 0.397711535 |
| homeostatic | 9dpa | 860.9723019 | 678.0104884 | 769.4913952 | -0.344118971 |
| homeostatic | 9dpa | 104.3527773 | 68.04541709 | 86.19909718 | -0.612926111 |
| homeostatic | 9dpa | 71.48152378 | 52.62803289 | 62.05477833 | -0.452998099 |
| homeostatic | 9dpa | 155.0804101 | 121.8832056 | 138.4818079 | -0.345992919 |
| homeostatic | 9dpa | 421.8154197 | 355.1581859 | 388.4868028 | -0.243699593 |
| homeostatic | 9dpa | 447.5540144 | 385.1510474 | 416.3525309 | -0.219129508 |
| homeostatic | 9dpa | 47.25353993 | 37.88484797 | 42.56919395 | -0.319729668 |
| homeostatic | 9dpa | 1011.766425 | 856.7412622 | 934.2538437 | -0.239587697 |
| homeostatic | 9dpa | 621.8228678 | 513.2293223 | 567.5260951 | -0.276962239 |
| homeostatic | 9dpa | 27.84286337 | 78.17315276 | 53.00800807 | 1.491135729 |
| homeostatic | 9dpa | 6587.379144 | 2420.273992 | 4503.826568 | -1.444587917 |
| homeostatic | 9dpa | 11.60429148 | 25.4390117 | 18.52165159 | 1.132145731 |
| homeostatic | 9dpa | 4004.858022 | 4394.629363 | 4199.743693 | 0.134089934 |
| homeostatic | 9dpa | 42.06363506 | 114.1867585 | 78.1251968 | 1.440965206 |
| homeostatic | 9dpa | 47.25059101 | 17.0378535 | 32.14422225 | -1.46478467 |
| homeostatic | 9dpa | 43.48256487 | 31.78541729 | 37.63399108 | -0.446262861 |
| homeostatic | 9dpa | 1717.229861 | 1362.529115 | 1539.879488 | -0.332870338 |
| homeostatic | 9dpa | 259.908944 | 91.03125677 | 175.4701004 | -1.512065324 |
| homeostatic | 9dpa | 382.8867618 | 474.3545909 | 428.6206763 | 0.309208506 |
| homeostatic | 9dpa | 239.9633489 | 210.5473387 | 225.2553438 | -0.189292462 |
| homeostatic | 9dpa | 51.47481541 | 30.97105018 | 41.2229328 | -0.739642315 |
| homeostatic | 9dpa | 93.18751214 | 109.0965033 | 101.1420077 | 0.234448028 |
| homeostatic | 9dpa | 96.86852156 | 56.69469206 | 76.78160681 | -0.770999157 |
| homeostatic | 9dpa | 63.87599821 | 22.93385337 | 43.40492579 | -1.478778611 |
| homeostatic | 9dpa | 413.6485172 | 462.4842068 | 438.066362 | 0.163377553 |
| homeostatic | 9dpa | 387.2330612 | 268.3402174 | 327.7866393 | -0.529086002 |
| homeostatic | 9dpa | 23.12714154 | 5.026613271 | 14.0768774 | -2.198558125 |
| homeostatic | 9dpa | 772.9834381 | 828.0587738 | 800.521106 | 0.0951433 |
| homeostatic | 9dpa | 67.26009882 | 46.71122996 | 56.98566439 | -0.512683676 |
| homeostatic | 9dpa | 293.1431688 | 363.890113 | 328.5166409 | 0.312638124 |
| homeostatic | 9dpa | 607.0429332 | 527.2251359 | 567.1340346 | -0.203868293 |
| homeostatic | 9dpa | 149.3697734 | 105.7929881 | 127.5813808 | -0.491603646 |
| homeostatic | 9dpa | 87.29940981 | 73.51906098 | 80.4092354 | -0.25702179 |
| homeostatic | 9dpa | 40.23522001 | 27.23299456 | 33.73410728 | -0.550576848 |

| | | | | | |
|---|---|---|---|---|---|
| homeostatic | 9dpa | 117.8880207 | 92.76865488 | 105.3283378 | -0.351787752 |
| homeostatic | 9dpa | 68.31090558 | 28.71161329 | 48.51125943 | -1.247733945 |
| homeostatic | 9dpa | 310.0745497 | 339.5472399 | 324.8108948 | 0.132586655 |
| homeostatic | 9dpa | 332.4229983 | 251.003826 | 291.7134121 | -0.406042682 |
| homeostatic | 9dpa | 33.1317779 | 13.02753708 | 23.07965749 | -1.342885463 |
| homeostatic | 9dpa | 743.8169047 | 807.3807347 | 775.5988197 | 0.11606434 |
| homeostatic | 9dpa | 129.1603597 | 197.3562304 | 163.258295 | 0.609608283 |
| homeostatic | 9dpa | 16295.0254 | 19457.05947 | 17876.04244 | 0.255966619 |
| homeostatic | 9dpa | 32.57076015 | 20.04501822 | 26.30788919 | -0.684129741 |
| homeostatic | 9dpa | 71.4908318 | 40.36433226 | 55.92758203 | -0.824139035 |
| homeostatic | 9dpa | 62.78029234 | 114.4878551 | 88.63407372 | 0.865253808 |
| homeostatic | 9dpa | 11355.22517 | 9747.694146 | 10551.45966 | -0.220067131 |
| homeostatic | 9dpa | 126.351947 | 245.1578593 | 185.7549031 | 0.95650103 |
| homeostatic | 9dpa | 577.8484521 | 529.8192702 | 553.8338612 | -0.128211065 |
| homeostatic | 9dpa | 48.07135206 | 31.54409774 | 39.8077249 | -0.598752062 |
| homeostatic | 9dpa | 174.5600979 | 133.9941023 | 154.2771001 | -0.379860149 |
| homeostatic | 9dpa | 1027.502176 | 1171.336591 | 1099.419384 | 0.191277707 |
| homeostatic | 9dpa | 152.5582036 | 206.1819878 | 179.3700957 | 0.432161757 |
| homeostatic | 9dpa | 24.73219373 | 44.55935711 | 34.64577542 | 0.853276704 |
| homeostatic | 9dpa | 60.83624016 | 14.62338064 | 37.7298104 | -2.057933251 |
| homeostatic | 9dpa | 474.2251178 | 529.8295776 | 502.0273477 | 0.157010577 |
| homeostatic | 9dpa | 3.050677596 | 34.09167843 | 18.57117801 | 3.488040839 |
| homeostatic | 9dpa | 163.1260234 | 143.5237385 | 153.324881 | -0.179030664 |
| homeostatic | 9dpa | 27.43742766 | 17.68933247 | 22.56338006 | -0.63386575 |
| homeostatic | 9dpa | 29613.06151 | 36314.19117 | 32963.62634 | 0.294282533 |
| homeostatic | 9dpa | 127.6859849 | 81.45067881 | 104.5683319 | -0.644075762 |
| homeostatic | 9dpa | 108.4402032 | 154.3950331 | 131.4176182 | 0.510386222 |
| homeostatic | 9dpa | 414.668852 | 608.5243862 | 511.5966191 | 0.551832928 |
| homeostatic | 9dpa | 209.6286652 | 263.1236233 | 236.3761442 | 0.329367738 |
| homeostatic | 9dpa | 2406.961663 | 2529.28503 | 2468.123346 | 0.073112689 |
| homeostatic | 9dpa | 11533.49918 | 12489.67745 | 12011.58832 | 0.115052924 |
| homeostatic | 9dpa | 571.0871269 | 520.5708667 | 545.8289968 | -0.133313309 |
| homeostatic | 9dpa | 114.4328346 | 59.99018579 | 87.21151017 | -0.931883921 |
| homeostatic | 9dpa | 327.594103 | 267.1937361 | 297.3939195 | -0.295884316 |
| homeostatic | 9dpa | 38.98188357 | 48.90863474 | 43.94525916 | 0.335253762 |
| homeostatic | 9dpa | 31.9337053 | 43.96686048 | 37.95028289 | 0.459201898 |
| homeostatic | 9dpa | 164.6300748 | 82.60816561 | 123.6191202 | -0.996485167 |
| homeostatic | 9dpa | 66.82716996 | 46.36460091 | 56.59588544 | -0.534358704 |
| homeostatic | 9dpa | 33.836625 | 21.81777946 | 27.82720223 | -0.631223327 |
| homeostatic | 9dpa | 1013.384056 | 1118.501424 | 1065.94274 | 0.14405486 |
| homeostatic | 9dpa | 80.07793847 | 31.44059914 | 55.7592688 | -1.348765075 |
| homeostatic | 9dpa | 75.27904738 | 60.45040974 | 67.86472856 | -0.324568117 |
| homeostatic | 9dpa | 73.81766057 | 51.97491629 | 62.89628843 | -0.50223098 |
| homeostatic | 9dpa | 213.6041847 | 241.9332526 | 227.7687186 | 0.180386804 |
| homeostatic | 9dpa | 140.3837407 | 98.11964703 | 119.2516938 | -0.512619035 |

| | | | | | |
|---|---|---|---|---|---|
| homeostatic | 9dpa | 362.1202674 | 327.4687499 | 344.7945086 | -0.141123584 |
| homeostatic | 9dpa | 1201.082747 | 1621.597364 | 1411.340055 | 0.432540283 |
| homeostatic | 9dpa | 511.9648835 | 370.4641197 | 441.2145016 | -0.468908845 |
| homeostatic | 9dpa | 42.8423591 | 31.00793044 | 36.92514477 | -0.4785387 |
| homeostatic | 9dpa | 422.2015741 | 529.4933568 | 475.8474654 | 0.326778112 |
| homeostatic | 9dpa | 46.83664976 | 35.89463744 | 41.3656436 | -0.378927837 |
| homeostatic | 9dpa | 41.8068195 | 59.25549114 | 50.53115532 | 0.499915788 |
| homeostatic | 9dpa | 103.066657 | 142.8587103 | 122.9626837 | 0.473608488 |
| homeostatic | 9dpa | 53.74043935 | 19.9429732 | 36.84170628 | -1.419900602 |
| homeostatic | 9dpa | 146.4288116 | 240.4183196 | 193.4235656 | 0.715222175 |
| homeostatic | 9dpa | 121.147938 | 63.32714028 | 92.23753915 | -0.932720402 |
| homeostatic | 9dpa | 188.9200227 | 277.2834583 | 233.1017405 | 0.553332599 |
| homeostatic | 9dpa | 269.4109165 | 312.0077094 | 290.709313 | 0.206986773 |
| homeostatic | 9dpa | 68.34145227 | 98.51458705 | 83.42801966 | 0.523993977 |
| homeostatic | 9dpa | 771.1404158 | 971.5352537 | 871.3378347 | 0.332629442 |
| homeostatic | 9dpa | 259.5294916 | 289.4865287 | 274.5080101 | 0.15825897 |
| homeostatic | 9dpa | 64.91348849 | 78.7896189 | 71.8515537 | 0.274234023 |
| homeostatic | 9dpa | 200.7192724 | 335.9555315 | 268.337402 | 0.744580658 |
| homeostatic | 9dpa | 81.3717329 | 61.20748099 | 71.28960694 | -0.421698359 |
| homeostatic | 9dpa | 193.1854391 | 296.2584424 | 244.7219407 | 0.616373319 |
| homeostatic | 9dpa | 61.56868237 | 46.00385312 | 53.78626775 | -0.431334382 |
| homeostatic | 9dpa | 150.6004923 | 81.63937103 | 116.1199317 | -0.88145087 |
| homeostatic | 9dpa | 37.00772265 | 61.18801325 | 49.09786795 | 0.72768198 |
| homeostatic | 9dpa | 20.77146038 | 30.3138379 | 25.54264914 | 0.553930101 |
| homeostatic | 9dpa | 32.52797988 | 20.46943135 | 26.49870561 | -0.652521622 |
| homeostatic | 9dpa | 34.68455658 | 20.19025013 | 27.43740335 | -0.796067784 |
| homeostatic | 9dpa | 109.2440059 | 90.38926921 | 99.81663758 | -0.281171698 |
| homeostatic | 9dpa | 49.13435437 | 39.29391518 | 44.21413478 | -0.316039076 |
| homeostatic | 9dpa | 126.960756 | 109.4903359 | 118.225546 | -0.225690422 |
| homeostatic | 9dpa | 47.70500467 | 32.85254934 | 40.27877701 | -0.542070408 |
| homeostatic | 9dpa | 29.76729502 | 22.19481975 | 25.98105739 | -0.419113778 |
| homeostatic | 9dpa | 88.03839659 | 145.1825965 | 116.6104965 | 0.722644327 |
| homeostatic | 9dpa | 185.88835 | 211.0094969 | 198.4489235 | 0.180183845 |
| homeostatic | 9dpa | 35.91615435 | 26.5672114 | 31.24168287 | -0.422542449 |
| homeostatic | 9dpa | 65.33326171 | 25.65924737 | 45.49625454 | -1.346980242 |
| homeostatic | 9dpa | 145.7198179 | 121.0434558 | 133.3816368 | -0.273258901 |
| homeostatic | 9dpa | 47.70548024 | 27.50401354 | 37.60474689 | -0.79400785 |
| homeostatic | 9dpa | 34817.46623 | 41243.16086 | 38030.31354 | 0.244348591 |
| homeostatic | 9dpa | 177.7222424 | 123.9071478 | 150.8146951 | -0.522209504 |
| homeostatic | 9dpa | 164.3652944 | 281.6452398 | 223.0052671 | 0.778489823 |
| homeostatic | 9dpa | 363.8817233 | 278.2800191 | 321.0808712 | -0.385782131 |
| homeostatic | 9dpa | 377.754375 | 483.1960176 | 430.4751963 | 0.354540598 |
| homeostatic | 9dpa | 15.20953553 | 46.4050408 | 30.80728816 | 1.606617507 |
| homeostatic | 9dpa | 12.40245462 | 79.75343276 | 46.07794369 | 2.679728555 |
| homeostatic | 9dpa | 284.1706416 | 214.8551516 | 249.5128966 | -0.408212294 |

| | | | | | |
|---|---|---|---|---|---|
| homeostatic | 9dpa | 688.417304 | 765.3068499 | 726.862077 | 0.15291885 |
| homeostatic | 9dpa | 108.8604696 | 30.10100326 | 69.48073641 | -1.855698946 |
| homeostatic | 9dpa | 430.3655729 | 485.0813187 | 457.7234458 | 0.173251628 |
| homeostatic | 9dpa | 310.9263305 | 666.3414259 | 488.6338782 | 1.099373404 |
| homeostatic | 9dpa | 49.85273371 | 30.96334045 | 40.40803708 | -0.689046915 |
| homeostatic | 9dpa | 110.0016534 | 199.6364582 | 154.8190558 | 0.861473189 |
| homeostatic | 9dpa | 29.57971236 | 87.99208808 | 58.78590022 | 1.571196921 |
| homeostatic | 9dpa | 52.92842634 | 4.889571329 | 28.90899883 | -3.450046184 |
| homeostatic | 9dpa | 23.12333473 | 45.47729512 | 34.30031493 | 0.972468823 |
| homeostatic | 9dpa | 259.0197907 | 206.2549115 | 232.6373511 | -0.331640352 |
| homeostatic | 9dpa | 198.0431533 | 243.1369216 | 220.5900375 | 0.297851553 |
| homeostatic | 9dpa | 148.0252712 | 244.7527934 | 196.3890323 | 0.726157797 |
| homeostatic | 9dpa | 373.8313765 | 238.8667506 | 306.3490635 | -0.649073316 |
| homeostatic | 9dpa | 36.03156453 | 17.995561 | 27.01356276 | -0.995979706 |
| homeostatic | 9dpa | 360.6467766 | 123.1103829 | 241.8785797 | -1.549520018 |
| homeostatic | 9dpa | 521.0473701 | 480.1189275 | 500.5831488 | -0.118580071 |
| homeostatic | 9dpa | 51.50176865 | 31.54594571 | 41.52385718 | -0.709051103 |
| homeostatic | 9dpa | 395.2239028 | 337.7444504 | 366.4841766 | -0.227345939 |
| homeostatic | 9dpa | 67.03020952 | 81.96154069 | 74.49587511 | 0.292367333 |
| homeostatic | 9dpa | 32.77409149 | 20.79867064 | 26.78638106 | -0.656770335 |
| homeostatic | 9dpa | 92.51330716 | 114.553522 | 103.5334146 | 0.31739807 |
| homeostatic | 9dpa | 47.21887653 | 27.64544964 | 37.43216308 | -0.756234435 |
| homeostatic | 9dpa | 31.68657249 | 13.63489823 | 22.66073536 | -1.218297462 |
| homeostatic | 9dpa | 322.5928966 | 360.1904201 | 341.3916583 | 0.162723739 |
| homeostatic | 9dpa | 32.36672034 | 88.09499241 | 60.23085638 | 1.446289201 |
| homeostatic | 9dpa | 248.2159555 | 299.4392153 | 273.8275854 | 0.269273964 |
| homeostatic | 9dpa | 106.6475879 | 60.14809615 | 83.39784205 | -0.829488088 |
| homeostatic | 9dpa | 3.897468693 | 81.86412231 | 42.8807955 | 4.392677289 |
| homeostatic | 9dpa | 350.5171584 | 300.2720236 | 325.394591 | -0.222952213 |
| homeostatic | 9dpa | 21.46370899 | 60.06031685 | 40.76201292 | 1.480077365 |
| homeostatic | 9dpa | 36.5109599 | 3.339331831 | 19.92514586 | -3.428579724 |
| homeostatic | 9dpa | 584.2265299 | 684.1506164 | 634.1885731 | 0.227400168 |
| homeostatic | 9dpa | 124.3211357 | 75.96609224 | 100.143614 | -0.710026884 |
| homeostatic | 9dpa | 156.5506793 | 69.80668351 | 113.1786814 | -1.159996778 |
| homeostatic | 9dpa | 12.96531932 | 31.63313881 | 22.29922907 | 1.286111293 |
| homeostatic | 9dpa | 68.63489752 | 57.2337677 | 62.93433261 | -0.269399129 |
| homeostatic | 9dpa | 104.2437824 | 90.63267237 | 97.43822737 | -0.2008903 |
| homeostatic | 9dpa | 68.98269437 | 56.6092062 | 62.79595028 | -0.279739056 |
| homeostatic | 9dpa | 843.9388137 | 923.9193019 | 883.9290578 | 0.133528406 |
| homeostatic | 9dpa | 159.1703987 | 131.0614716 | 145.1159351 | -0.2852995 |
| homeostatic | 9dpa | 114.2040992 | 148.5047626 | 131.3544309 | 0.381138117 |
| homeostatic | 9dpa | 57.06908228 | 17.16801779 | 37.11855004 | -1.728397056 |
| homeostatic | 9dpa | 1574.746912 | 1893.797974 | 1734.272443 | 0.26538843 |
| homeostatic | 9dpa | 253.3637721 | 324.5504254 | 288.9570987 | 0.356258949 |
| homeostatic | 9dpa | 76.65402295 | 27.07585004 | 51.86493649 | -1.498851072 |

| | | | | | |
|---|---|---|---|---|---|
| homeostatic | 9dpa | 414.0042964 | 460.143313 | 437.0738047 | 0.156582417 |
| homeostatic | 9dpa | 63.75282204 | 33.0377236 | 48.39527282 | -0.962269454 |
| homeostatic | 9dpa | 52.15347986 | 37.80927484 | 44.98137735 | -0.469497306 |
| homeostatic | 9dpa | 67.09409728 | 39.92502279 | 53.50956004 | -0.748208499 |
| homeostatic | 9dpa | 25.16957028 | 46.56149286 | 35.86553157 | 0.889878038 |
| homeostatic | 9dpa | 76.47738092 | 43.10914691 | 59.79326391 | -0.823086788 |
| homeostatic | 9dpa | 318.3941384 | 288.3546523 | 303.3743954 | -0.13559868 |
| homeostatic | 9dpa | 52.20889116 | 30.05573191 | 41.13231154 | -0.794289285 |
| homeostatic | 9dpa | 755.0506622 | 974.2124374 | 864.6315498 | 0.367929349 |
| homeostatic | 9dpa | 472.0620554 | 419.5050378 | 445.7835466 | -0.172359969 |
| homeostatic | 9dpa | 34.5016534 | 26.26486821 | 30.38326081 | -0.400874467 |
| homeostatic | 9dpa | 890.966528 | 790.2727158 | 840.6196219 | -0.174154241 |
| homeostatic | 9dpa | 91.61315611 | 73.22083837 | 82.41699724 | -0.32585105 |
| homeostatic | 9dpa | 115.68461 | 86.67223903 | 101.1784245 | -0.406633864 |
| homeostatic | 9dpa | 47780.09472 | 67097.8129 | 57438.95381 | 0.489855922 |
| homeostatic | 9dpa | 54.07096861 | 21.24509882 | 37.65803371 | -1.362468451 |
| homeostatic | 9dpa | 275.4507376 | 368.8658205 | 322.1582791 | 0.41854166 |
| homeostatic | 9dpa | 540.7071564 | 599.6706974 | 570.1889269 | 0.149538665 |
| homeostatic | 9dpa | 575.7225022 | 672.9004817 | 624.311492 | 0.226401732 |
| homeostatic | 9dpa | 24.43418833 | 45.003132 | 34.71866016 | 0.885346934 |
| homeostatic | 9dpa | 287.0374839 | 323.3386957 | 305.1880898 | 0.169079711 |
| homeostatic | 9dpa | 99.26791414 | 83.45740237 | 91.36265825 | -0.245117015 |
| homeostatic | 9dpa | 1088.633402 | 1261.454212 | 1175.043807 | 0.212840666 |
| homeostatic | 9dpa | 81.4276598 | 35.56511385 | 58.49638683 | -1.201390633 |
| homeostatic | 9dpa | 14.67374109 | 26.10083738 | 20.38728924 | 0.820639268 |
| homeostatic | 9dpa | 40.45843847 | 74.75640882 | 57.60742364 | 0.890313075 |
| homeostatic | 9dpa | 73.37659495 | 132.3454432 | 102.8610191 | 0.849284499 |
| homeostatic | 9dpa | 895.0621476 | 977.6533714 | 936.3577595 | 0.129388042 |
| homeostatic | 9dpa | 150.5191623 | 49.53680518 | 100.0279838 | -1.606192024 |
| homeostatic | 9dpa | 175.1133666 | 90.77643667 | 132.9449016 | -0.943841246 |
| homeostatic | 9dpa | 13.86671635 | 89.70635035 | 51.78653335 | 2.695287213 |
| homeostatic | 9dpa | 215.4052532 | 174.5192119 | 194.9622326 | -0.30886364 |
| homeostatic | 9dpa | 242.3801886 | 345.4124921 | 293.8963404 | 0.510280022 |
| homeostatic | 9dpa | 101.7990767 | 74.82694833 | 88.31301252 | -0.440941513 |
| homeostatic | 9dpa | 109.6313753 | 16.19670503 | 62.91404016 | -2.765325482 |
| homeostatic | 9dpa | 244.4615718 | 316.5983243 | 280.529948 | 0.37521948 |
| homeostatic | 9dpa | 13.07108213 | 39.157562 | 26.11432206 | 1.5798259 |
| homeostatic | 9dpa | 1103.414867 | 1186.850292 | 1145.132579 | 0.106450395 |
| homeostatic | 9dpa | 91.0599758 | 28.89499052 | 59.97748316 | -1.658038048 |
| homeostatic | 9dpa | 499.0746389 | 533.0396244 | 516.0571317 | 0.095921656 |
| homeostatic | 9dpa | 275.7292961 | 237.9319453 | 256.8306207 | -0.214092857 |
| homeostatic | 9dpa | 287.3110068 | 217.625453 | 252.4682299 | -0.400542987 |
| homeostatic | 9dpa | 36.46982676 | 15.59953386 | 26.03468031 | -1.220554366 |
| homeostatic | 9dpa | 36.14024712 | 63.80573223 | 49.97298967 | 0.819259774 |
| homeostatic | 9dpa | 80.55332399 | 138.1249253 | 109.3391247 | 0.775595587 |

| | | | | | |
|---|---|---|---|---|---|
| homeostatic | 9dpa | 19.92912875 | 29.43873075 | 24.68392975 | 0.565198227 |
| homeostatic | 9dpa | 503.318574 | 360.9156264 | 432.1171002 | -0.478379871 |
| homeostatic | 9dpa | 2016.082096 | 1751.33671 | 1883.709403 | -0.202440172 |
| homeostatic | 9dpa | 91.11186837 | 49.76901378 | 70.44044107 | -0.870855427 |
| homeostatic | 9dpa | 41.28539584 | 26.01445313 | 33.64992448 | -0.656868667 |
| homeostatic | 9dpa | 21.33815056 | 31.86586694 | 26.60200875 | 0.572347405 |
| homeostatic | 9dpa | 37.52879396 | 61.68637771 | 49.60758584 | 0.71527808 |
| homeostatic | 9dpa | 35.42391542 | 20.52538907 | 27.97465225 | -0.788605648 |
| homeostatic | 9dpa | 17.40167078 | 29.89406606 | 23.64786842 | 0.769987082 |
| homeostatic | 9dpa | 22.87674755 | 62.34237769 | 42.60956262 | 1.449302188 |
| homeostatic | 9dpa | 71.06603688 | 43.5892364 | 57.32763664 | -0.705065811 |
| homeostatic | 9dpa | 3815.389408 | 3386.086372 | 3600.73789 | -0.171884899 |
| homeostatic | 9dpa | 36.5345398 | 103.4512828 | 69.9929113 | 1.502724005 |
| homeostatic | 9dpa | 26.05711214 | 10.39292699 | 18.22501956 | -1.309353856 |
| homeostatic | 9dpa | 28.22086568 | 45.46982022 | 36.84534295 | 0.697305667 |
| homeostatic | 9dpa | 258.4404429 | 198.3493488 | 228.3948959 | -0.381253683 |
| homeostatic | 9dpa | 1212.242955 | 1074.137843 | 1143.190399 | -0.175016401 |
| homeostatic | 9dpa | 34.2936201 | 49.88286998 | 42.08824504 | 0.530231633 |
| homeostatic | 9dpa | 24797.20171 | 20501.35723 | 22649.27947 | -0.274436552 |
| homeostatic | 9dpa | 14.59536223 | 66.94898592 | 40.77217407 | 2.195691148 |
| homeostatic | 9dpa | 37.90419906 | 79.00965588 | 58.45692747 | 1.061987431 |
| homeostatic | 9dpa | 122.2507765 | 73.28671605 | 97.7687463 | -0.735120768 |
| homeostatic | 9dpa | 84.75340896 | 65.63783024 | 75.1956196 | -0.369917429 |
| homeostatic | 9dpa | 346.0677045 | 594.3145112 | 470.1911079 | 0.779568764 |
| homeostatic | 9dpa | 193.7926736 | 362.1418122 | 277.9672429 | 0.902721076 |
| homeostatic | 9dpa | 236.7732946 | 131.0287986 | 183.9010466 | -0.8531889 |
| homeostatic | 9dpa | 31491.35028 | 35514.79498 | 33503.07263 | 0.173516755 |
| homeostatic | 9dpa | 87.11754539 | 120.2338187 | 103.675682 | 0.461289676 |
| homeostatic | 9dpa | 116.301191 | 17.24562577 | 66.77340839 | -2.753284447 |
| homeostatic | 9dpa | 157.6398255 | 128.5669127 | 143.1033691 | -0.299845623 |
| homeostatic | 9dpa | 38.38848837 | 28.07124634 | 33.22986736 | -0.439477001 |
| homeostatic | 9dpa | 82.83140717 | 7.360461496 | 45.09593433 | -3.494100205 |
| homeostatic | 9dpa | 738.9686452 | 809.9962726 | 774.4824589 | 0.134885322 |
| homeostatic | 9dpa | 83.84184324 | 56.43898064 | 70.14041194 | -0.569305903 |
| homeostatic | 9dpa | 66.99361992 | 39.41198251 | 53.20280122 | -0.76582022 |
| homeostatic | 9dpa | 62.73208239 | 81.14014425 | 71.93611332 | 0.371657856 |
| homeostatic | 9dpa | 257.5399304 | 918.3803399 | 587.9601352 | 1.834275828 |
| homeostatic | 9dpa | 27.76430942 | 73.09143497 | 50.42787219 | 1.395262037 |
| homeostatic | 9dpa | 40.83785348 | 20.17886145 | 30.50835746 | -1.016609391 |
| homeostatic | 9dpa | 39.13252334 | 53.8218115 | 46.47716742 | 0.455006301 |
| homeostatic | 9dpa | 104.839571 | 50.43983456 | 77.63970276 | -1.055667613 |
| homeostatic | 9dpa | 34.21728164 | 8.715854058 | 21.46656785 | -1.955666999 |
| homeostatic | 9dpa | 36.11049532 | 8.914969539 | 22.51273243 | -2.001631295 |
| homeostatic | 9dpa | 4179.33708 | 4608.76352 | 4394.0503 | 0.141365433 |
| homeostatic | 9dpa | 112.8330019 | 164.6749713 | 138.7539866 | 0.547210075 |

| | | | | | |
|---|---|---|---|---|---|
| homeostatic | 9dpa | 49.48501566 | 32.40179718 | 40.94340642 | -0.598187515 |
| homeostatic | 9dpa | 26.95992281 | 12.21524694 | 19.58758488 | -1.12716542 |
| homeostatic | 9dpa | 85.65813834 | 144.6229093 | 115.1405238 | 0.756297064 |
| homeostatic | 9dpa | 89.22938407 | 111.0645263 | 100.1469552 | 0.321115365 |
| homeostatic | 9dpa | 440.8740091 | 245.1967048 | 343.0353569 | -0.848655125 |
| homeostatic | 9dpa | 5.554600943 | 37.07745348 | 21.31602721 | 2.743331928 |
| homeostatic | 9dpa | 78.80833415 | 123.4871148 | 101.1477245 | 0.648795031 |
| homeostatic | 9dpa | 48.28933121 | 68.5738949 | 58.43161306 | 0.49819693 |
| homeostatic | 9dpa | 119.3193018 | 143.234759 | 131.2770304 | 0.270416767 |
| homeostatic | 9dpa | 120.5210084 | 94.56267129 | 107.5418398 | -0.357797775 |
| homeostatic | 9dpa | 563.9179343 | 497.9321377 | 530.925036 | -0.180054642 |
| homeostatic | 9dpa | 127.5305575 | 111.6174585 | 119.574008 | -0.192543264 |
| homeostatic | 9dpa | 40.26072197 | 3.840231605 | 22.05047679 | -3.370374724 |
| homeostatic | 9dpa | 97.22732068 | 22.55491627 | 59.89111847 | -2.105389704 |
| homeostatic | 9dpa | 43.00431586 | 16.83848837 | 29.92140211 | -1.346820021 |
| homeostatic | 9dpa | 140.6648481 | 275.5683629 | 208.1166055 | 0.971806503 |
| homeostatic | 9dpa | 80.71956054 | 56.96330463 | 68.84143258 | -0.505682184 |
| homeostatic | 9dpa | 41.44090371 | 53.12432532 | 47.28261451 | 0.371988208 |
| homeostatic | 9dpa | 77.58912403 | 144.0586821 | 110.8239031 | 0.894675969 |
| homeostatic | 9dpa | 26.74301648 | 13.90050401 | 20.32176025 | -0.927089728 |
| homeostatic | 9dpa | 38.73252038 | 70.52304782 | 54.6277841 | 0.867297367 |
| homeostatic | 9dpa | 324.0936141 | 218.263173 | 271.1783936 | -0.568760455 |
| homeostatic | 9dpa | 97.68481338 | 74.12623384 | 85.90552361 | -0.392512224 |
| homeostatic | 9dpa | 185.7400022 | 118.50699 | 152.1234961 | -0.64843183 |
| homeostatic | 9dpa | 42.86718368 | 33.97208649 | 38.41963509 | -0.346951463 |
| homeostatic | 9dpa | 26.64043084 | 36.58074965 | 31.61059025 | 0.448507876 |
| homeostatic | 9dpa | 6.313976896 | 37.4558817 | 21.8849293 | 2.558637531 |
| homeostatic | 9dpa | 166.4996022 | 222.8376346 | 194.6686184 | 0.418286959 |
| homeostatic | 9dpa | 115.373127 | 80.15452193 | 97.76382446 | -0.534432338 |
| homeostatic | 9dpa | 253.7490633 | 194.4259248 | 224.0874941 | -0.378235151 |
| homeostatic | 9dpa | 52.4757261 | 91.00996301 | 71.74284456 | 0.797074058 |
| homeostatic | 9dpa | 5.701462092 | 39.98731221 | 22.84438715 | 2.805704815 |
| homeostatic | 9dpa | 14778.24131 | 15763.32131 | 15270.78131 | 0.093140868 |
| homeostatic | 9dpa | 182.559664 | 104.4715936 | 143.5156288 | -0.806978869 |
| homeostatic | 9dpa | 212.0124888 | 234.5067143 | 223.2596015 | 0.142416344 |
| homeostatic | 9dpa | 73.60901182 | 28.36196774 | 50.98548978 | -1.36973886 |
| homeostatic | 9dpa | 1223.04589 | 1386.22412 | 1304.635005 | 0.180001251 |
| homeostatic | 9dpa | 39.5891403 | 1.77666312 | 20.68290171 | -4.482548905 |
| homeostatic | 9dpa | 1024.49286 | 1310.647141 | 1167.57 | 0.354974504 |
| homeostatic | 9dpa | 77.47029319 | 109.3764605 | 93.42337687 | 0.495574457 |
| homeostatic | 9dpa | 262.8592513 | 233.8592628 | 248.359257 | -0.173001581 |
| homeostatic | 9dpa | 140.6912769 | 12.52079679 | 76.60603687 | -3.489785804 |
| homeostatic | 9dpa | 46.25445534 | 67.69004471 | 56.97225003 | 0.54731394 |
| homeostatic | 9dpa | 22.89803601 | 33.15437411 | 28.02620506 | 0.536608032 |
| homeostatic | 9dpa | 81.51848702 | 65.68905842 | 73.60377272 | -0.316833293 |

| | | | | | |
|---|---|---|---|---|---|
| homeostatic | 9dpa | 177.9324672 | 218.8487787 | 198.390623 | 0.301276994 |
| homeostatic | 9dpa | 13.0218359 | 49.64142269 | 31.33162929 | 1.929606904 |
| homeostatic | 9dpa | 1151.138433 | 921.2659216 | 1036.202177 | -0.321870045 |
| homeostatic | 9dpa | 292.6797511 | 201.3801284 | 247.0299398 | -0.539144954 |
| homeostatic | 9dpa | 92.90055192 | 116.4984892 | 104.6995206 | 0.333315862 |
| homeostatic | 9dpa | 55.06520588 | 18.0108329 | 36.53801939 | -1.615059111 |
| homeostatic | 9dpa | 302.7454504 | 401.9763679 | 352.3609092 | 0.408495289 |
| homeostatic | 9dpa | 203.6216433 | 232.2728415 | 217.9472424 | 0.196200505 |
| homeostatic | 9dpa | 29.0888759 | 53.15418461 | 41.12153025 | 0.876103055 |
| homeostatic | 9dpa | 1428.63772 | 1561.085714 | 1494.861717 | 0.127286011 |
| homeostatic | 9dpa | 141.9049788 | 122.4935644 | 132.1992716 | -0.210051002 |
| homeostatic | 9dpa | 98.6999316 | 82.75489228 | 90.72741194 | -0.247691133 |
| homeostatic | 9dpa | 3474.157598 | 2962.555836 | 3218.356717 | -0.229601821 |
| homeostatic | 9dpa | 44.39212603 | 61.15025908 | 52.77119255 | 0.450119451 |
| homeostatic | 9dpa | 46.26625539 | 35.97497336 | 41.12061438 | -0.378203907 |
| homeostatic | 9dpa | 67.18304252 | 35.20929942 | 51.19617097 | -0.94043718 |
| homeostatic | 9dpa | 43.00858864 | 75.46457827 | 59.23658346 | 0.807427969 |
| homeostatic | 9dpa | 74.08595903 | 58.79877792 | 66.44236847 | -0.336321855 |
| homeostatic | 9dpa | 400.6756859 | 503.2244703 | 451.9500781 | 0.328017207 |
| homeostatic | 9dpa | 53.22325127 | 20.10943933 | 36.6663453 | -1.401883232 |
| homeostatic | 9dpa | 112.4657814 | 148.0664009 | 130.2660912 | 0.394029783 |
| homeostatic | 9dpa | 123.2258341 | 162.6111302 | 142.9184821 | 0.39872475 |
| homeostatic | 9dpa | 168.2782975 | 212.5412332 | 190.4097654 | 0.3393211 |
| homeostatic | 9dpa | 190.7392532 | 108.9701082 | 149.8546807 | -0.805579961 |
| homeostatic | 9dpa | 2271.015286 | 2493.54068 | 2382.277983 | 0.135513778 |
| homeostatic | 9dpa | 23.08797574 | 65.04414721 | 44.06606147 | 1.49591673 |
| homeostatic | 9dpa | 546.3706168 | 459.8442397 | 503.1074282 | -0.2495944 |
| homeostatic | 9dpa | 109.0622992 | 184.2853193 | 146.6738093 | 0.755276875 |
| homeostatic | 9dpa | 89.43753906 | 76.09220439 | 82.76487172 | -0.23860215 |
| homeostatic | 9dpa | 124.0221845 | 160.3757603 | 142.1989724 | 0.372194585 |
| homeostatic | 9dpa | 19.27721331 | 41.23019773 | 30.25370552 | 1.090292016 |
| homeostatic | 9dpa | 1559.941479 | 1113.990572 | 1336.966026 | -0.485844242 |
| homeostatic | 9dpa | 8.250617158 | 30.18561002 | 19.21811359 | 1.863829713 |
| homeostatic | 9dpa | 219.7749444 | 277.0834213 | 248.4291828 | 0.33528168 |
| homeostatic | 9dpa | 131.8971692 | 255.3037045 | 193.6004368 | 0.951801128 |
| homeostatic | 9dpa | 227.3950692 | 167.6091617 | 197.5021155 | -0.438784572 |
| homeostatic | 9dpa | 747.1426753 | 600.8838776 | 674.0132765 | -0.316682393 |
| homeostatic | 9dpa | 261.255036 | 237.5103345 | 249.3826853 | -0.133847616 |
| homeostatic | 9dpa | 27.09101862 | 38.08766193 | 32.58934027 | 0.490370733 |
| homeostatic | 9dpa | 35.01746746 | 19.46476282 | 27.24111514 | -0.858258167 |
| homeostatic | 9dpa | 1204.01894 | 273.0588531 | 738.5388967 | -2.14095739 |
| homeostatic | 9dpa | 68.6685555 | 48.28189159 | 58.47522355 | -0.499036762 |
| homeostatic | 9dpa | 192.239129 | 168.4967966 | 180.3679628 | -0.178818126 |
| homeostatic | 9dpa | 28.81745383 | 45.63850493 | 37.22797938 | 0.670115892 |
| homeostatic | 9dpa | 82.46477977 | 62.90730678 | 72.68604328 | -0.399538506 |

| | | | | | |
|---|---|---|---|---|---|
| homeostatic | 9dpa | 69.22025993 | 88.38071226 | 78.8004861 | 0.348152647 |
| homeostatic | 9dpa | 109.9981433 | 92.47549424 | 101.2368187 | -0.24038326 |
| homeostatic | 9dpa | 1103.033146 | 1372.289128 | 1237.661137 | 0.31589218 |
| homeostatic | 9dpa | 352.3446313 | 299.567734 | 325.9561827 | -0.231006795 |
| homeostatic | 9dpa | 405.7098719 | 463.8523189 | 434.7810954 | 0.191491776 |
| homeostatic | 9dpa | 44.04449485 | 30.9216974 | 37.48309612 | -0.498451719 |
| homeostatic | 9dpa | 50.6756748 | 219.0362434 | 134.8559591 | 2.111076783 |
| homeostatic | 9dpa | 32.29201506 | 46.99877455 | 39.64539481 | 0.536440375 |
| homeostatic | 9dpa | 323.7786112 | 279.9370915 | 301.8578514 | -0.21385254 |
| homeostatic | 9dpa | 607.9327993 | 459.1737314 | 533.5532654 | -0.405608997 |
| homeostatic | 9dpa | 76.47511244 | 7.179563436 | 41.82733794 | -3.402694271 |
| homeostatic | 9dpa | 40.79681866 | 25.76484447 | 33.28083156 | -0.663435042 |
| homeostatic | 9dpa | 69.64032203 | 47.35888271 | 58.49960237 | -0.547080283 |
| homeostatic | 9dpa | 341.4330044 | 260.2050193 | 300.8190119 | -0.388677304 |
| homeostatic | 9dpa | 561.6906733 | 359.9616493 | 460.8261613 | -0.642604497 |
| homeostatic | 9dpa | 41.62074198 | 29.52549339 | 35.57311769 | -0.478177753 |
| homeostatic | 9dpa | 24.59537822 | 45.43457318 | 35.0149757 | 0.887993243 |
| homeostatic | 9dpa | 23851.30171 | 25158.86433 | 24505.08302 | 0.077213134 |
| homeostatic | 9dpa | 9.276502208 | 58.65950479 | 33.9680035 | 2.660344517 |
| homeostatic | 9dpa | 29.14996839 | 13.74565927 | 21.44781383 | -1.092486441 |
| homeostatic | 9dpa | 53.82205755 | 35.38760531 | 44.60483143 | -0.604986944 |
| homeostatic | 9dpa | 23.69785765 | 32.23164842 | 27.96475304 | 0.435588308 |
| homeostatic | 9dpa | 43.34521556 | 11.27116072 | 27.30818814 | -1.944577329 |
| homeostatic | 9dpa | 247.6297135 | 212.9562468 | 230.2929802 | -0.213261892 |
| homeostatic | 9dpa | 361.5894505 | 396.4535707 | 379.0215106 | 0.133616243 |
| homeostatic | 9dpa | 18.25607032 | 71.26451097 | 44.76029065 | 1.960939854 |
| homeostatic | 9dpa | 854.8487805 | 1008.667331 | 931.7580556 | 0.240063467 |
| homeostatic | 9dpa | 8.346411154 | 50.54286934 | 29.44464025 | 2.601880171 |
| homeostatic | 9dpa | 65.79165838 | 51.29941957 | 58.54553898 | -0.369130115 |
| homeostatic | 9dpa | 187.9820394 | 87.25750233 | 137.6197709 | -1.103415086 |
| homeostatic | 9dpa | 152.6647559 | 128.6486375 | 140.6566967 | -0.25237907 |
| homeostatic | 9dpa | 210.5263171 | 271.4440261 | 240.9851716 | 0.36483098 |
| homeostatic | 9dpa | 53.71579397 | 89.95658691 | 71.83619044 | 0.743665078 |
| homeostatic | 9dpa | 200.1805586 | 238.9769273 | 219.5787429 | 0.256986681 |
| homeostatic | 9dpa | 561.4732319 | 652.1378535 | 606.8055427 | 0.216943479 |
| homeostatic | 9dpa | 38.77540133 | 27.85912692 | 33.31726412 | -0.457064856 |
| homeostatic | 9dpa | 1704.550318 | 1877.603576 | 1791.076947 | 0.140573277 |
| homeostatic | 9dpa | 221.4903925 | 76.99805742 | 149.2442249 | -1.522137542 |
| homeostatic | 9dpa | 461.6369434 | 293.7490019 | 377.6929727 | -0.652013717 |
| homeostatic | 9dpa | 23.44464844 | 40.03069668 | 31.73767256 | 0.772091083 |
| homeostatic | 9dpa | 77.74496266 | 110.2642319 | 94.00459728 | 0.501901035 |
| homeostatic | 9dpa | 79.9632552 | 148.0236344 | 113.9934448 | 0.889482978 |
| homeostatic | 9dpa | 27.27815979 | 41.18106182 | 34.2296108 | 0.58653365 |
| homeostatic | 9dpa | 34.88576344 | 16.77397419 | 25.82986881 | -1.069128463 |
| homeostatic | 9dpa | 104.9440359 | 339.159481 | 222.0517584 | 1.692182373 |

| | | | | | |
|---|---|---|---|---|---|
| homeostatic | 9dpa | 30.68244277 | 46.64483386 | 38.66363831 | 0.601294141 |
| homeostatic | 9dpa | 50.31595935 | 36.86469578 | 43.59032756 | -0.439220357 |
| homeostatic | 9dpa | 39.61571504 | 20.33427557 | 29.9749953 | -0.951336757 |
| homeostatic | 9dpa | 2276.837906 | 2617.30407 | 2447.070988 | 0.201734072 |
| homeostatic | 9dpa | 74.39432504 | 62.3699279 | 68.38212647 | -0.26088319 |
| homeostatic | 9dpa | 232.9880055 | 168.6254226 | 200.8067141 | -0.469347839 |
| homeostatic | 9dpa | 25.98701822 | 47.84781539 | 36.9174168 | 0.87636376 |
| homeostatic | 9dpa | 215.8470314 | 284.0491678 | 249.9480996 | 0.398468535 |
| homeostatic | 9dpa | 77.19868816 | 110.9750962 | 94.08689217 | 0.521092541 |
| homeostatic | 9dpa | 37.24586162 | 27.45103812 | 32.34844987 | -0.429373923 |
| homeostatic | 9dpa | 194.4324908 | 152.3109018 | 173.3716963 | -0.348785791 |
| homeostatic | 9dpa | 52.02848629 | 34.11706292 | 43.07277461 | -0.603059229 |
| homeostatic | 9dpa | 47.06026607 | 66.30950399 | 56.68488503 | 0.497716935 |
| homeostatic | 9dpa | 134.9563579 | 112.1937063 | 123.5750321 | -0.27197929 |
| homeostatic | 9dpa | 79.66553957 | 133.8151432 | 106.7403414 | 0.748426842 |
| homeostatic | 9dpa | 441.2422371 | 360.2977585 | 400.7699978 | -0.293935096 |
| homeostatic | 9dpa | 82.76352578 | 128.4163808 | 105.5899533 | 0.63575316 |
| homeostatic | 9dpa | 129.787329 | 106.8019811 | 118.2946551 | -0.293934529 |
| homeostatic | 9dpa | 75.97362794 | 44.9564847 | 60.46505632 | -0.757984763 |
| homeostatic | 9dpa | 83.69023574 | 58.30490094 | 70.99756834 | -0.524790809 |
| homeostatic | 9dpa | 539.4269363 | 625.4711987 | 582.4490675 | 0.212755078 |
| homeostatic | 9dpa | 58.75626738 | 90.57885376 | 74.66756057 | 0.620880664 |
| homeostatic | 9dpa | 559.0921269 | 473.0444291 | 516.068278 | -0.244870557 |
| homeostatic | 9dpa | 77.80576297 | 56.7222622 | 67.26401259 | -0.463488222 |
| homeostatic | 9dpa | 1687.873505 | 1475.011662 | 1581.442583 | -0.193183163 |
| homeostatic | 9dpa | 95.75514751 | 126.3266903 | 111.0409189 | 0.395023724 |
| homeostatic | 9dpa | 31.41958936 | 18.64857687 | 25.03408311 | -0.767728497 |
| homeostatic | 9dpa | 26.79329575 | 15.68927851 | 21.24128713 | -0.773120673 |
| homeostatic | 9dpa | 64.97770723 | 13.50682226 | 39.24226474 | -2.262929641 |
| homeostatic | 9dpa | 156.6020091 | 126.5972272 | 141.5996182 | -0.309951746 |
| homeostatic | 9dpa | 1991.940984 | 1888.774842 | 1940.357913 | -0.077344475 |
| homeostatic | 9dpa | 67.2604713 | 84.52547935 | 75.89297533 | 0.322865074 |
| homeostatic | 9dpa | 231.69744 | 157.4605214 | 194.5789807 | -0.559448426 |
| homeostatic | 9dpa | 111.9403839 | 135.5068072 | 123.7235956 | 0.277114335 |
| homeostatic | 9dpa | 9625.146526 | 10795.38387 | 10210.2652 | 0.165760644 |
| homeostatic | 9dpa | 34.1373961 | 66.90562327 | 50.52150969 | 0.974769516 |
| homeostatic | 9dpa | 66.81165413 | 47.96449844 | 57.38807628 | -0.476992519 |
| homeostatic | 9dpa | 33.27404194 | 61.08246822 | 47.17825508 | 0.870209933 |
| homeostatic | 9dpa | 567.4448699 | 662.3194659 | 614.8821679 | 0.226106091 |
| homeostatic | 9dpa | 38.16993821 | 22.65994359 | 30.4149409 | -0.748955408 |
| homeostatic | 9dpa | 59.91412568 | 74.12017039 | 67.01714804 | 0.305106502 |
| homeostatic | 9dpa | 322.141167 | 269.9695798 | 296.0553734 | -0.255796991 |
| homeostatic | 9dpa | 9214.054687 | 7494.785118 | 8354.419903 | -0.298049992 |
| homeostatic | 9dpa | 201.8861366 | 9.922140854 | 105.9041387 | -4.346403996 |
| homeostatic | 9dpa | 23.17955011 | 5.477945974 | 14.32874804 | -2.066983851 |

| | | | | | |
|---|---|---|---|---|---|
| homeostatic | 9dpa | 103.7710029 | 77.94220451 | 90.85660371 | -0.407860936 |
| homeostatic | 9dpa | 213.7070839 | 250.6388507 | 232.1729673 | 0.23125136 |
| homeostatic | 9dpa | 34.25247584 | 159.8414768 | 97.04697632 | 2.221356127 |
| homeostatic | 9dpa | 436.7048438 | 583.3280176 | 510.0164307 | 0.418634522 |
| homeostatic | 9dpa | 22.14597019 | 10.80039594 | 16.47318306 | -1.043181985 |
| homeostatic | 9dpa | 30.38037181 | 62.17519147 | 46.27778164 | 1.028559181 |
| homeostatic | 9dpa | 33.95020154 | 14.07490251 | 24.01255202 | -1.283329497 |
| homeostatic | 9dpa | 153.4770969 | 114.6962462 | 134.0866716 | -0.420364322 |
| homeostatic | 9dpa | 153.4770969 | 114.6962462 | 134.0866716 | -0.420364322 |
| homeostatic | 9dpa | 546.5261302 | 391.7654975 | 469.1458139 | -0.480552471 |
| homeostatic | 9dpa | 118.8441375 | 59.20822881 | 89.02618313 | -1.010293558 |
| homeostatic | 9dpa | 80.2797439 | 46.19479787 | 63.23727088 | -0.790158314 |
| homeostatic | 9dpa | 101.7522159 | 9.390933632 | 55.57157476 | -3.438958821 |
| homeostatic | 9dpa | 468.6239455 | 530.9434838 | 499.7837147 | 0.181342927 |
| homeostatic | 9dpa | 137.1628007 | 93.65396802 | 115.4083843 | -0.554127278 |
| homeostatic | 9dpa | 2233.84356 | 2086.219154 | 2160.031357 | -0.099671846 |
| homeostatic | 9dpa | 198.7140358 | 229.2604252 | 213.9872305 | 0.205084726 |
| homeostatic | 9dpa | 84.2013058 | 13.44632115 | 48.82381348 | -2.654672492 |
| homeostatic | 9dpa | 73.70026669 | 44.18372134 | 58.94199401 | -0.746613684 |
| homeostatic | 9dpa | 215.6961529 | 188.0302628 | 201.8632078 | -0.196040742 |
| homeostatic | 9dpa | 752.065539 | 898.1700905 | 825.1178147 | 0.258035412 |
| homeostatic | 9dpa | 25.14358574 | 69.13757633 | 47.14058103 | 1.455328596 |
| homeostatic | 9dpa | 1345.82485 | 1238.28348 | 1292.054165 | -0.119147197 |
| homeostatic | 9dpa | 47.11304648 | 29.83430008 | 38.47367328 | -0.668079543 |
| homeostatic | 9dpa | 48.99475455 | 33.44989973 | 41.22232714 | -0.551921852 |
| homeostatic | 9dpa | 134.6983802 | 74.65351579 | 104.675948 | -0.852956028 |
| homeostatic | 9dpa | 153.629985 | 100.9466904 | 127.2883377 | -0.609883204 |
| homeostatic | 9dpa | 79.03998027 | 64.25115041 | 71.64556534 | -0.305606071 |
| homeostatic | 9dpa | 51.54492929 | 30.57107409 | 41.05800169 | -0.757795044 |
| homeostatic | 9dpa | 308.0958955 | 262.2402905 | 285.168093 | -0.237233439 |
| homeostatic | 9dpa | 75.82056781 | 94.00364215 | 84.91210498 | 0.307776633 |
| homeostatic | 9dpa | 113.852631 | 58.01253655 | 85.93258377 | -0.968781726 |
| homeostatic | 9dpa | 38.67271066 | 63.70834645 | 51.19052856 | 0.711640131 |
| homeostatic | 9dpa | 252.7728677 | 457.2440648 | 355.0084663 | 0.85539629 |
| homeostatic | 9dpa | 169.94486 | 143.0786006 | 156.5117303 | -0.250822598 |
| homeostatic | 9dpa | 31.4797867 | 23.44821667 | 27.46400169 | -0.445650709 |
| homeostatic | 9dpa | 19.81533598 | 44.21920432 | 32.01727015 | 1.165157024 |
| homeostatic | 9dpa | 55.84167345 | 5.433553325 | 30.63761339 | -3.360628786 |
| homeostatic | 9dpa | 99.32407218 | 68.99974649 | 84.16190934 | -0.530182987 |
| homeostatic | 9dpa | 37.77187981 | 55.09013247 | 46.43100614 | 0.547339925 |
| homeostatic | 9dpa | 43.29403348 | 26.68702173 | 34.99052761 | -0.696275742 |
| homeostatic | 9dpa | 19.13598078 | 40.51270444 | 29.82434261 | 1.087676072 |
| homeostatic | 9dpa | 117.541201 | 82.58596793 | 100.0635845 | -0.505417075 |
| homeostatic | 9dpa | 221.0595274 | 276.7359578 | 248.8977426 | 0.326998516 |
| homeostatic | 9dpa | 23.16823747 | 40.32526806 | 31.74675276 | 0.810033491 |

| | | | | | |
|---|---|---|---|---|---|
| homeostatic | 9dpa | 68.46851343 | 55.1473988 | 61.80795612 | -0.299550882 |
| homeostatic | 9dpa | 332.358613 | 384.4810742 | 358.4198436 | 0.208282318 |
| homeostatic | 9dpa | 41.77690251 | 21.24209374 | 31.50949813 | -0.988198743 |
| homeostatic | 9dpa | 158.4192447 | 122.0320394 | 140.225642 | -0.378911023 |
| homeostatic | 9dpa | 269.822247 | 179.1058793 | 224.4640632 | -0.589966359 |
| homeostatic | 9dpa | 212.4724902 | 239.1639593 | 225.8182248 | 0.17163211 |
| homeostatic | 9dpa | 144.2617152 | 107.7624429 | 126.012079 | -0.417760878 |
| homeostatic | 9dpa | 110.0341315 | 90.04353824 | 100.0388349 | -0.281142101 |
| homeostatic | 9dpa | 1480.787828 | 1351.572301 | 1416.180064 | -0.13222029 |
| homeostatic | 9dpa | 18.3110634 | 47.77225839 | 33.04166089 | 1.3865642 |
| homeostatic | 9dpa | 465.3216666 | 564.2220288 | 514.7718477 | 0.280443486 |
| homeostatic | 9dpa | 166.929358 | 198.1746976 | 182.5520278 | 0.244986476 |
| homeostatic | 9dpa | 129.5375881 | 104.6356649 | 117.0866265 | -0.306762281 |
| homeostatic | 9dpa | 6.495781155 | 37.83135114 | 22.16356615 | 2.541674743 |
| homeostatic | 9dpa | 106.2413293 | 134.136643 | 120.1889862 | 0.333456019 |
| homeostatic | 9dpa | 744.2240978 | 795.41472 | 769.8194089 | 0.096092676 |
| homeostatic | 9dpa | 53.58281095 | 42.51535608 | 48.04908352 | -0.328435557 |
| homeostatic | 9dpa | 434.5422585 | 517.8888058 | 476.2155321 | 0.251512039 |
| homeostatic | 9dpa | 92.84620315 | 50.18994013 | 71.51807164 | -0.884041324 |
| homeostatic | 9dpa | 199.4973872 | 141.1314186 | 170.3144029 | -0.499727892 |
| homeostatic | 9dpa | 237.6311034 | 306.9479236 | 272.2895135 | 0.370876913 |
| homeostatic | 9dpa | 193.652609 | 150.676443 | 172.164526 | -0.362243416 |
| homeostatic | 9dpa | 1370.316077 | 898.9248182 | 1134.620447 | -0.608260661 |
| homeostatic | 9dpa | 63.20125985 | 44.20329274 | 53.70227629 | -0.513623554 |
| homeostatic | 9dpa | 79.72030457 | 37.33897587 | 58.52964022 | -1.10000719 |
| homeostatic | 9dpa | 215.5695211 | 144.1751432 | 179.8723322 | -0.581990723 |
| homeostatic | 9dpa | 1913.475241 | 776.8851182 | 1345.18018 | -1.300612656 |
| homeostatic | 9dpa | 83.72344111 | 58.84214161 | 71.28279136 | -0.504969398 |
| homeostatic | 9dpa | 320.8825877 | 297.8158537 | 309.3492207 | -0.10991635 |
| homeostatic | 9dpa | 36.8501921 | 9.592970867 | 23.22158148 | -1.939287548 |
| homeostatic | 9dpa | 852.7206338 | 776.3168861 | 814.5187599 | -0.133390344 |
| homeostatic | 9dpa | 79.89587724 | 7.680463211 | 43.78817022 | -3.369051469 |
| homeostatic | 9dpa | 79.64159495 | 59.10624969 | 69.37392232 | -0.419607923 |
| homeostatic | 9dpa | 145.6610632 | 234.1206785 | 189.8908709 | 0.683434311 |
| homeostatic | 9dpa | 357.3189992 | 243.976254 | 300.6476266 | -0.550783533 |
| homeostatic | 9dpa | 91.53295472 | 31.96004283 | 61.74649878 | -1.522580849 |
| homeostatic | 9dpa | 1215.274981 | 1323.869449 | 1269.572215 | 0.1225668 |
| homeostatic | 9dpa | 45.85496999 | 30.43835614 | 38.14666306 | -0.605968749 |
| homeostatic | 9dpa | 34.18757276 | 44.58811207 | 39.38784242 | 0.369612914 |
| homeostatic | 9dpa | 6621.869733 | 7449.316545 | 7035.593139 | 0.169920883 |
| homeostatic | 9dpa | 277.1619336 | 309.507601 | 293.3347673 | 0.156690397 |
| homeostatic | 9dpa | 75.71014984 | 113.0653022 | 94.38772602 | 0.579392491 |
| homeostatic | 9dpa | 56.53883592 | 46.55119339 | 51.54501466 | -0.282496728 |
| homeostatic | 9dpa | 1449.979003 | 1333.406608 | 1391.692806 | -0.120308434 |
| homeostatic | 9dpa | 156.9713127 | 224.0823007 | 190.5268067 | 0.511431948 |

| | | | | | |
|---|---|---|---|---|---|
| homeostatic | 9dpa | 23.08437705 | 37.82972398 | 30.45705051 | 0.717243441 |
| homeostatic | 9dpa | 137.1849635 | 98.30354211 | 117.7442528 | -0.475842366 |
| homeostatic | 9dpa | 701.4301947 | 610.9125168 | 656.1713557 | -0.198940052 |
| homeostatic | 9dpa | 67.12151119 | 43.59176477 | 55.35663798 | -0.621270876 |
| homeostatic | 9dpa | 19.68872548 | 81.49382105 | 50.59127327 | 2.04682176 |
| homeostatic | 9dpa | 165.857634 | 105.6453935 | 135.7515138 | -0.654198525 |
| homeostatic | 9dpa | 1206.666585 | 1310.843693 | 1258.755139 | 0.122289718 |
| homeostatic | 9dpa | 4887.916319 | 4290.484991 | 4589.200655 | -0.188142455 |
| homeostatic | 9dpa | 48.26276407 | 65.00232241 | 56.63254324 | 0.417758052 |
| homeostatic | 9dpa | 31.49647056 | 62.50409393 | 47.00028225 | 0.988021985 |
| homeostatic | 9dpa | 61.79798553 | 35.4320308 | 48.61500816 | -0.81471435 |
| homeostatic | 9dpa | 21.73880899 | 39.07304848 | 30.40592874 | 0.83490309 |
| homeostatic | 9dpa | 967.5429054 | 765.5313671 | 866.5371363 | -0.338287946 |
| homeostatic | 9dpa | 168.2437444 | 143.9374127 | 156.0905785 | -0.231675157 |
| homeostatic | 9dpa | 35.83288877 | 48.78657528 | 42.30973203 | 0.450555498 |
| homeostatic | 9dpa | 93.41995043 | 64.10366284 | 78.76180663 | -0.53551091 |
| homeostatic | 9dpa | 315.7136593 | 274.5424559 | 295.1280576 | -0.202101066 |
| homeostatic | 9dpa | 165.3831299 | 90.38690651 | 127.8850182 | -0.868987323 |
| homeostatic | 9dpa | 460.663072 | 380.9488662 | 420.8059691 | -0.273221866 |
| homeostatic | 9dpa | 21441.07351 | 16162.57673 | 18801.82512 | -0.407764078 |
| homeostatic | 9dpa | 47.61495663 | 35.52186017 | 41.5684084 | -0.420116645 |
| homeostatic | 9dpa | 224.2985694 | 250.5929551 | 237.4457623 | 0.161560819 |
| homeostatic | 9dpa | 1109.17272 | 1242.344708 | 1175.758714 | 0.16387504 |
| homeostatic | 9dpa | 58.55793921 | 38.25755199 | 48.4077456 | -0.610741985 |
| homeostatic | 9dpa | 65.56558579 | 83.31379904 | 74.43969241 | 0.344724808 |
| homeostatic | 9dpa | 3.616778167 | 37.76861562 | 20.69269689 | 3.388541374 |
| homeostatic | 9dpa | 144.1029915 | 205.1644964 | 174.6337439 | 0.511346933 |
| homeostatic | 9dpa | 32.09796492 | 47.15828182 | 39.62812337 | 0.555054757 |
| homeostatic | 9dpa | 30.05636875 | 38.53423326 | 34.295301 | 0.357601769 |
| homeostatic | 9dpa | 192.2691106 | 169.5343305 | 180.9017206 | -0.192159333 |
| homeostatic | 9dpa | 111.1811076 | 54.48940587 | 82.83525674 | -1.035947544 |
| homeostatic | 9dpa | 2674.209822 | 2500.426807 | 2587.318315 | -0.095807949 |
| homeostatic | 9dpa | 139.2790002 | 88.22379415 | 113.7513972 | -0.656651181 |
| homeostatic | 9dpa | 1041.20257 | 1492.751109 | 1266.976839 | 0.519997404 |
| homeostatic | 9dpa | 16.61869674 | 41.71022766 | 29.1644622 | 1.330492913 |
| homeostatic | 9dpa | 120.512154 | 139.2622378 | 129.8871959 | 0.205905361 |
| homeostatic | 9dpa | 43.74507387 | 54.23379824 | 48.98943605 | 0.300102712 |
| homeostatic | 9dpa | 125.8371681 | 171.6636198 | 148.750394 | 0.450259945 |
| homeostatic | 9dpa | 44.34544063 | 32.04384877 | 38.1946447 | -0.460646351 |
| homeostatic | 9dpa | 273.0030472 | 245.3093048 | 259.156176 | -0.152809232 |
| homeostatic | 9dpa | 31.13797742 | 22.85688137 | 26.9974294 | -0.424461874 |
| homeostatic | 9dpa | 24.90912511 | 35.18172109 | 30.0454231 | 0.492595295 |
| homeostatic | 9dpa | 69.58815119 | 40.85886981 | 55.2235105 | -0.778694818 |
| homeostatic | 9dpa | 14.67419129 | 41.50358979 | 28.08889054 | 1.499874154 |
| homeostatic | 9dpa | 99.15040292 | 84.57619335 | 91.86329813 | -0.237048699 |

| | | | | | |
|---|---|---|---|---|---|
| homeostatic | 9dpa | 195501.5325 | 225734.4998 | 210618.0162 | 0.20744807 |
| homeostatic | 9dpa | 33.85883246 | 24.48026013 | 29.16954629 | -0.470188328 |
| homeostatic | 9dpa | 55.58344383 | 80.55181008 | 68.06762696 | 0.53339942 |
| homeostatic | 9dpa | 95.38791503 | 66.59070888 | 80.98931196 | -0.52170593 |
| homeostatic | 9dpa | 98.28505208 | 49.64561216 | 73.96533212 | -0.986342892 |
| homeostatic | 9dpa | 422.1324379 | 487.2704172 | 454.7014276 | 0.207898806 |
| homeostatic | 9dpa | 382.4010428 | 297.5602012 | 339.980622 | -0.3599292 |
| homeostatic | 9dpa | 326.7913196 | 382.3631848 | 354.5772522 | 0.224506555 |
| homeostatic | 9dpa | 111.4298089 | 147.8776768 | 129.6537429 | 0.410212837 |
| homeostatic | 9dpa | 44.13311353 | 35.19114452 | 39.66212902 | -0.322792305 |
| homeostatic | 9dpa | 150.0409263 | 102.1703423 | 126.1056343 | -0.55130329 |
| homeostatic | 9dpa | 406.7325018 | 192.4356632 | 299.5840825 | -1.081549948 |
| homeostatic | 9dpa | 1508.303477 | 2428.08714 | 1968.195308 | 0.686981599 |
| homeostatic | 9dpa | 385.9479095 | 293.7733464 | 339.860628 | -0.392569792 |
| homeostatic | 9dpa | 72.4833248 | 43.64767494 | 58.06549987 | -0.721981263 |
| homeostatic | 9dpa | 703.4405303 | 893.5556538 | 798.498092 | 0.34533135 |
| homeostatic | 9dpa | 46.89830319 | 104.9650527 | 75.93167795 | 1.162906961 |
| homeostatic | 9dpa | 555.6831785 | 626.6665501 | 591.1748643 | 0.173509708 |
| homeostatic | 9dpa | 20.30019236 | 59.73624746 | 40.01821991 | 1.556945843 |
| homeostatic | 9dpa | 67.77319945 | 95.76534192 | 81.76927068 | 0.498610993 |
| homeostatic | 9dpa | 35.43826864 | 13.77466418 | 24.60646641 | -1.359352548 |
| homeostatic | 9dpa | 574.8008325 | 443.3547649 | 509.0777987 | -0.373632411 |
| homeostatic | 9dpa | 204.1358671 | 179.339361 | 191.737614 | -0.18276449 |
| homeostatic | 9dpa | 32.007851 | 24.55084359 | 28.27934729 | -0.376698874 |
| homeostatic | 9dpa | 596.0002242 | 534.8206559 | 565.4104401 | -0.158121911 |
| homeostatic | 9dpa | 462.1671874 | 389.041118 | 425.6041527 | -0.250309213 |
| homeostatic | 9dpa | 57.6116136 | 69.61000222 | 63.61080791 | 0.280560448 |
| homeostatic | 9dpa | 178.1122973 | 125.3232773 | 151.7177873 | -0.511093479 |
| homeostatic | 9dpa | 14.71670369 | 37.02033607 | 25.86851988 | 1.326518602 |
| homeostatic | 9dpa | 25.71098762 | 42.06425649 | 33.88762206 | 0.712745641 |
| homeostatic | 9dpa | 314.6544901 | 356.6654284 | 335.6599592 | 0.182960801 |
| homeostatic | 9dpa | 54.45713918 | 75.87690973 | 65.16702445 | 0.47659422 |
| homeostatic | 9dpa | 164.4270345 | 107.7525617 | 136.0897981 | -0.609678804 |
| homeostatic | 9dpa | 3705.52019 | 3384.185859 | 3544.853024 | -0.130341796 |
| homeostatic | 9dpa | 218.6653289 | 253.3244542 | 235.9948916 | 0.219147626 |
| homeostatic | 9dpa | 139.6980328 | 288.975146 | 214.3365894 | 1.048891554 |
| homeostatic | 9dpa | 33.23936711 | 17.71289165 | 25.47612938 | -0.909559549 |
| homeostatic | 9dpa | 60.20906075 | 3.005398648 | 31.6072297 | -4.309773502 |
| homeostatic | 9dpa | 194.7078406 | 138.9832499 | 166.8455453 | -0.485615218 |
| homeostatic | 9dpa | 34.86062542 | 92.15562224 | 63.50812383 | 1.401306156 |
| homeostatic | 9dpa | 36.23454498 | 23.09361423 | 29.66407961 | -0.641196152 |
| homeostatic | 9dpa | 47.06434081 | 7.648511664 | 27.35642624 | -2.61232706 |
| homeostatic | 9dpa | 54.25450148 | 25.76051819 | 40.00750984 | -1.068372179 |
| homeostatic | 9dpa | 41.44642489 | 29.30552138 | 35.37597313 | -0.50036467 |
| homeostatic | 9dpa | 35.59900204 | 89.64900622 | 62.62400413 | 1.333032923 |

| | | | | | |
|---|---|---|---|---|---|
| homeostatic | 9dpa | 53.54520869 | 36.73379879 | 45.13950374 | -0.549097241 |
| homeostatic | 9dpa | 1493.982392 | 1365.455715 | 1429.719053 | -0.130501643 |
| homeostatic | 9dpa | 3.637637447 | 39.37974525 | 21.50869135 | 3.435843387 |
| homeostatic | 9dpa | 96.91074444 | 145.5282219 | 121.2194832 | 0.588579789 |
| homeostatic | 9dpa | 176.7884715 | 37.32613092 | 107.0573012 | -2.245358758 |
| homeostatic | 9dpa | 22.8389682 | 2.139187456 | 12.48907783 | -3.445508265 |
| homeostatic | 9dpa | 65.28134925 | 38.20327544 | 51.74231235 | -0.777215925 |
| homeostatic | 9dpa | 6.088477721 | 64.88179014 | 35.48513393 | 3.407941468 |
| homeostatic | 9dpa | 31.88555333 | 41.16198435 | 36.52376884 | 0.367911876 |
| homeostatic | 9dpa | 38.09730547 | 70.20720449 | 54.15225498 | 0.885593476 |
| homeostatic | 9dpa | 67.0146729 | 50.84882004 | 58.93174647 | -0.412928423 |
| homeostatic | 9dpa | 156.6896228 | 182.5915865 | 169.6406047 | 0.218607126 |
| homeostatic | 9dpa | 99.63229323 | 36.16306708 | 67.89768016 | -1.463225733 |
| homeostatic | 9dpa | 66.21697138 | 43.59346376 | 54.90521757 | -0.601760284 |
| homeostatic | 9dpa | 176.7848725 | 297.4392972 | 237.1120849 | 0.749194126 |
| homeostatic | 9dpa | 487.5553913 | 452.7281792 | 470.1417852 | -0.108040243 |
| homeostatic | 9dpa | 272.5230869 | 207.3193779 | 239.9212324 | -0.393750372 |
| homeostatic | 9dpa | 448.7831021 | 266.7361676 | 357.7596349 | -0.749459562 |
| homeostatic | 9dpa | 250.3773624 | 227.6733075 | 239.025335 | -0.131737428 |
| homeostatic | 9dpa | 21.19036098 | 57.58475839 | 39.38755968 | 1.438298827 |
| homeostatic | 9dpa | 270.1335277 | 182.7184927 | 226.4260102 | -0.562463502 |
| homeostatic | 9dpa | 140.1357833 | 80.88595061 | 110.510867 | -0.793811212 |
| homeostatic | 9dpa | 19.17757377 | 78.57284253 | 48.87520815 | 2.031127565 |
| homeostatic | 9dpa | 46.53985113 | 90.88434639 | 68.71209876 | 0.967660389 |
| homeostatic | 9dpa | 210.441929 | 156.6778963 | 183.5599126 | -0.425966186 |
| homeostatic | 9dpa | 102.436059 | 146.4230709 | 124.429565 | 0.510822484 |
| homeostatic | 9dpa | 381.5345698 | 420.4485464 | 400.9915581 | 0.146871636 |
| homeostatic | 9dpa | 360.5204324 | 267.7761003 | 314.1482663 | -0.42880421 |
| homeostatic | 9dpa | 729.597965 | 633.2116107 | 681.4047878 | -0.206072552 |
| homeostatic | 9dpa | 146.0533315 | 200.7549189 | 173.4041252 | 0.459159831 |
| homeostatic | 9dpa | 24.33397296 | 64.21074919 | 44.27236107 | 1.395930718 |
| homeostatic | 9dpa | 18.69503991 | 35.76342583 | 27.22923287 | 0.945425554 |
| homeostatic | 9dpa | 447.5716538 | 486.9100026 | 467.2408282 | 0.121908551 |
| homeostatic | 9dpa | 148.2048425 | 205.5019589 | 176.8534007 | 0.471532029 |
| homeostatic | 9dpa | 82.83922913 | 50.76917327 | 66.8042012 | -0.704972677 |
| homeostatic | 9dpa | 1251.772957 | 1158.941377 | 1205.357167 | -0.113135424 |
| homeostatic | 9dpa | 69.07035925 | 55.52515274 | 62.29775599 | -0.327461583 |
| homeostatic | 9dpa | 150.5347675 | 36.61912215 | 93.57694484 | -2.037379455 |
| homeostatic | 9dpa | 217.1740619 | 133.6543598 | 175.4142108 | -0.700408051 |
| homeostatic | 9dpa | 82.18862361 | 44.40524538 | 63.29693449 | -0.885810736 |
| homeostatic | 9dpa | 67.54063045 | 54.22551519 | 60.88307282 | -0.313648654 |
| homeostatic | 9dpa | 17805.23072 | 19607.96405 | 18706.59739 | 0.139148854 |
| homeostatic | 9dpa | 695.7425987 | 767.1259171 | 731.4342579 | 0.142248947 |
| homeostatic | 9dpa | 117.6553398 | 86.14344121 | 101.8993905 | -0.438775925 |
| homeostatic | 9dpa | 656.913274 | 347.6854446 | 502.2993593 | -0.917309988 |

| | | | | | |
|---|---|---|---|---|---|
| homeostatic | 9dpa | 127.3291511 | 227.0232006 | 177.1761758 | 0.836824248 |
| homeostatic | 9dpa | 271.2020946 | 244.2974606 | 257.7497776 | -0.154493627 |
| homeostatic | 9dpa | 57.46524856 | 82.08903075 | 69.77713966 | 0.512524404 |
| homeostatic | 9dpa | 129.921112 | 111.5638972 | 120.7425046 | -0.216490083 |
| homeostatic | 9dpa | 4005.313109 | 4384.010634 | 4194.661872 | 0.13031467 |
| homeostatic | 9dpa | 769.2297827 | 868.2356173 | 818.7327 | 0.173609202 |
| homeostatic | 9dpa | 59.13002211 | 23.36252511 | 41.24627361 | -1.336376257 |
| homeostatic | 9dpa | 52.27345212 | 39.20136251 | 45.73740731 | -0.407731431 |
| homeostatic | 9dpa | 29.06065702 | 42.15289018 | 35.6067736 | 0.533734595 |
| homeostatic | 9dpa | 1358.78757 | 1244.049074 | 1301.418322 | -0.12562101 |
| homeostatic | 9dpa | 23.69986761 | 104.692993 | 64.1964303 | 2.144285083 |
| homeostatic | 9dpa | 45.21952442 | 12.12236848 | 28.67094645 | -1.894443101 |
| homeostatic | 9dpa | 43.37874162 | 119.6355639 | 81.50715276 | 1.464198507 |
| homeostatic | 9dpa | 128.3036686 | 188.7449957 | 158.5243322 | 0.557810735 |
| homeostatic | 9dpa | 24.60989411 | 64.77380511 | 44.69184961 | 1.395263145 |
| homeostatic | 9dpa | 31.81758623 | 49.13452665 | 40.47605644 | 0.62355798 |
| homeostatic | 9dpa | 93.30647915 | 14.64696983 | 53.97672449 | -2.670964414 |
| homeostatic | 9dpa | 103.496811 | 75.67747529 | 89.58714312 | -0.457229424 |
| homeostatic | 9dpa | 156.2075556 | 137.1725146 | 146.6900351 | -0.18825909 |
| homeostatic | 9dpa | 6738.94202 | 7344.480413 | 7041.711216 | 0.124504204 |
| homeostatic | 9dpa | 17.20412173 | 33.61514396 | 25.40963285 | 0.96075314 |
| homeostatic | 9dpa | 208.9610956 | 126.545041 | 167.7530683 | -0.726286909 |
| homeostatic | 9dpa | 133.977564 | 164.403435 | 149.1904995 | 0.289231893 |
| homeostatic | 9dpa | 59.61243405 | 33.16001717 | 46.38622561 | -0.841764597 |
| homeostatic | 9dpa | 994.6931268 | 1075.420228 | 1035.056677 | 0.111730282 |
| homeostatic | 9dpa | 25.15305161 | 51.17571554 | 38.16438357 | 1.027704253 |
| homeostatic | 9dpa | 285.338097 | 200.3208721 | 242.8294846 | -0.508500374 |
| homeostatic | 9dpa | 205.093564 | 240.7961621 | 222.944863 | 0.236024282 |
| homeostatic | 9dpa | 60.10066435 | 88.55014157 | 74.32540296 | 0.555070407 |
| homeostatic | 9dpa | 11.58539624 | 76.14775306 | 43.86657465 | 2.716278939 |
| homeostatic | 9dpa | 199.266085 | 130.1274316 | 164.6967583 | -0.612317041 |
| homeostatic | 9dpa | 414.4990096 | 378.0471765 | 396.2730931 | -0.131960186 |
| homeostatic | 9dpa | 103.5362068 | 78.54044454 | 91.03832565 | -0.403161129 |
| homeostatic | 9dpa | 150.7275258 | 52.45561946 | 101.5915727 | -1.522614505 |
| homeostatic | 9dpa | 318.8418657 | 435.2856541 | 377.0637599 | 0.448353374 |
| homeostatic | 9dpa | 178.4753353 | 93.51417886 | 135.9947571 | -0.92802065 |
| homeostatic | 9dpa | 148.1638667 | 92.96900496 | 120.5664358 | -0.671877923 |
| homeostatic | 9dpa | 40.40837278 | 106.3639139 | 73.38614334 | 1.393753476 |
| homeostatic | 9dpa | 817.2435206 | 689.6901924 | 753.4668565 | -0.245148695 |
| homeostatic | 9dpa | 446.9910477 | 395.7762436 | 421.3836457 | -0.176305006 |
| homeostatic | 9dpa | 238.5188563 | 269.3831326 | 253.9509945 | 0.183552698 |
| homeostatic | 9dpa | 45.9916986 | 65.75320469 | 55.87245165 | 0.510484491 |
| homeostatic | 9dpa | 96.89608967 | 23.5353467 | 60.21571818 | -2.045784674 |
| homeostatic | 9dpa | 36.03559193 | 13.12730367 | 24.5814478 | -1.444083674 |
| homeostatic | 9dpa | 20.03364122 | 34.40796002 | 27.22080062 | 0.775807113 |

| | | | | | |
|---|---|---|---|---|---|
| homeostatic | 9dpa | 44.65667544 | 29.31657891 | 36.98662717 | -0.597138789 |
| homeostatic | 9dpa | 204.7877997 | 99.19590492 | 151.9918523 | -1.047108957 |
| homeostatic | 9dpa | 62.15419425 | 39.43749504 | 50.79584465 | -0.652946789 |
| homeostatic | 9dpa | 15.83538235 | 32.84521605 | 24.3402992 | 1.051730891 |
| homeostatic | 9dpa | 72.30238131 | 101.5313734 | 86.91687734 | 0.492686755 |
| homeostatic | 9dpa | 91.23342147 | 36.51207582 | 63.87274865 | -1.316541967 |
| homeostatic | 9dpa | 45.21165247 | 11.78175893 | 28.4967057 | -1.9478444 |
| homeostatic | 9dpa | 140.4575981 | 122.2852253 | 131.3714117 | -0.19506467 |
| homeostatic | 9dpa | 27.37184944 | 38.89547064 | 33.13366004 | 0.52254307 |
| homeostatic | 9dpa | 258.3625239 | 161.8536841 | 210.108104 | -0.677323948 |
| homeostatic | 9dpa | 1289.937837 | 1425.276401 | 1357.607119 | 0.144381265 |
| homeostatic | 9dpa | 12.57223494 | 35.49231762 | 24.03227628 | 1.495620278 |
| homeostatic | 9dpa | 55.1645587 | 84.63134845 | 69.89795358 | 0.623738469 |
| homeostatic | 9dpa | 288.4126308 | 371.6590332 | 330.035832 | 0.367188622 |
| homeostatic | 9dpa | 38.65477333 | 169.2865571 | 103.9706652 | 2.129112596 |
| homeostatic | 9dpa | 35.40316028 | 44.261517 | 39.83233864 | 0.32704022 |
| homeostatic | 9dpa | 46.05717221 | 62.87502874 | 54.46610048 | 0.465127636 |
| homeostatic | 9dpa | 41.8324657 | 65.05493274 | 53.44369922 | 0.628878794 |
| homeostatic | 9dpa | 247.3606 | 297.8520834 | 272.6063417 | 0.266129107 |
| homeostatic | 9dpa | 33273.96469 | 39225.2499 | 36249.60729 | 0.237406409 |
| homeostatic | 9dpa | 97.73654828 | 116.7864816 | 107.261515 | 0.259673959 |
| homeostatic | 9dpa | 176.2784697 | 213.0779937 | 194.6782317 | 0.269396105 |
| homeostatic | 9dpa | 26.08065835 | 109.9574481 | 68.01905321 | 2.074887875 |
| homeostatic | 9dpa | 413.6282783 | 500.3969671 | 457.0126227 | 0.27305613 |
| homeostatic | 9dpa | 89.20560059 | 49.62786466 | 69.41673263 | -0.841036458 |
| homeostatic | 9dpa | 33.60204751 | 47.37371298 | 40.48788025 | 0.494004671 |
| homeostatic | 9dpa | 40.02502921 | 28.30101524 | 34.16302222 | -0.484113339 |
| homeostatic | 9dpa | 89.01275858 | 41.98543629 | 65.49909743 | -1.088576005 |
| homeostatic | 9dpa | 125.8806659 | 87.06824688 | 106.4744564 | -0.534728369 |
| homeostatic | 9dpa | 4.676962432 | 47.52969701 | 26.10332972 | 3.344647541 |
| homeostatic | 9dpa | 39.94677309 | 10.08517809 | 25.01597559 | -1.977339986 |
| homeostatic | 9dpa | 102.0007754 | 81.42757245 | 91.71417393 | -0.334606452 |
| homeostatic | 9dpa | 41.48149363 | 26.03479518 | 33.7581444 | -0.653830194 |
| homeostatic | 9dpa | 1731.913359 | 1881.796667 | 1806.855013 | 0.119943849 |
| homeostatic | 9dpa | 6.387691003 | 21.83787328 | 14.11278214 | 1.763177483 |
| homeostatic | 9dpa | 82.55128975 | 68.54322054 | 75.54725515 | -0.263689178 |
| homeostatic | 9dpa | 39.81056055 | 10.31883233 | 25.06469644 | -1.936691562 |
| homeostatic | 9dpa | 54.03029903 | 91.20526135 | 72.61778019 | 0.748484591 |
| homeostatic | 9dpa | 281.7596678 | 151.8619689 | 216.8108183 | -0.892845357 |
| homeostatic | 9dpa | 386.0562938 | 482.3592072 | 434.2077505 | 0.320186591 |
| homeostatic | 9dpa | 19.78703545 | 39.59893102 | 29.69298324 | 1.003312793 |
| homeostatic | 9dpa | 93.23069774 | 116.7583105 | 104.9945041 | 0.321913705 |
| homeostatic | 9dpa | 398.0904431 | 442.9740277 | 420.5322354 | 0.15181753 |
| homeostatic | 9dpa | 255.5767448 | 211.5609562 | 233.5688505 | -0.275633508 |
| homeostatic | 9dpa | 72.18578998 | 42.12891966 | 57.15735482 | -0.773502185 |

| | | | | | |
|---|---|---|---|---|---|
| homeostatic | 9dpa | 593.210939 | 467.1646516 | 530.1877953 | -0.342726374 |
| homeostatic | 9dpa | 104.3603139 | 90.00407219 | 97.18219307 | -0.209483621 |
| homeostatic | 9dpa | 36.73462196 | 55.62460518 | 46.17961357 | 0.601219061 |
| homeostatic | 9dpa | 120.5508544 | 11.68766141 | 66.1192579 | -3.360440496 |
| homeostatic | 9dpa | 441.4880451 | 518.808126 | 480.1480855 | 0.231380222 |
| homeostatic | 9dpa | 11.16010185 | 24.43363929 | 17.79687057 | 1.122573135 |
| homeostatic | 9dpa | 106.0936606 | 125.1721611 | 115.6329108 | 0.234976792 |
| homeostatic | 9dpa | 86.71017449 | 127.3462854 | 107.02823 | 0.557089276 |
| homeostatic | 9dpa | 39.30909101 | 3.779863182 | 21.5444771 | -3.377815807 |
| homeostatic | 9dpa | 98.72853107 | 68.79742166 | 83.76297637 | -0.52413018 |
| homeostatic | 9dpa | 45.63105997 | 91.21828524 | 68.4246726 | 0.997027652 |
| homeostatic | 9dpa | 2566.617373 | 3963.875851 | 3265.246612 | 0.627201377 |
| homeostatic | 9dpa | 103.1121927 | 72.29797423 | 87.70508348 | -0.518432358 |
| homeostatic | 9dpa | 17.22138231 | 26.99511478 | 22.10824854 | 0.641273825 |
| homeostatic | 9dpa | 45.17748847 | 34.90421215 | 40.04085031 | -0.383154031 |
| homeostatic | 9dpa | 81.66749124 | 69.11221248 | 75.38985186 | -0.255400864 |
| homeostatic | 9dpa | 61.52316507 | 6.010797295 | 33.76698118 | -3.343168481 |
| homeostatic | 9dpa | 78.85141981 | 144.0190727 | 111.4352463 | 0.87046792 |
| homeostatic | 9dpa | 91.8563928 | 34.39316946 | 63.12478113 | -1.412246517 |
| homeostatic | 9dpa | 19.86108047 | 28.19438312 | 24.0277318 | 0.516053065 |
| homeostatic | 9dpa | 60.138524 | 81.40001207 | 70.76926803 | 0.426218211 |
| homeostatic | 9dpa | 66.05934822 | 82.67832726 | 74.36883774 | 0.309172064 |
| homeostatic | 9dpa | 38.94462376 | 117.1621176 | 78.05337066 | 1.587840314 |
| homeostatic | 9dpa | 149.4541869 | 125.8056418 | 137.6299143 | -0.255593421 |
| homeostatic | 9dpa | 33.55375089 | 25.93514798 | 29.74444943 | -0.360785987 |
| homeostatic | 9dpa | 72.54917225 | 60.01418372 | 66.28167798 | -0.27058344 |
| homeostatic | 9dpa | 213.2471081 | 364.7525007 | 288.9998044 | 0.773233852 |
| homeostatic | 9dpa | 563.5801525 | 501.6934962 | 532.6368243 | -0.16740799 |
| homeostatic | 9dpa | 44.37243743 | 68.49348967 | 56.43296355 | 0.62017188 |
| homeostatic | 9dpa | 145.2824761 | 117.5316684 | 131.4070722 | -0.300553575 |
| homeostatic | 9dpa | 3621.18427 | 3873.383103 | 3747.283686 | 0.096936729 |
| homeostatic | 9dpa | 90.41562053 | 278.4327507 | 184.4241856 | 1.622357601 |
| homeostatic | 9dpa | 369.0678991 | 408.5065171 | 388.7872081 | 0.149539705 |
| homeostatic | 9dpa | 143.3020116 | 13.69126051 | 78.49663605 | -3.382362479 |
| homeostatic | 9dpa | 473.1515573 | 586.4132563 | 529.7824068 | 0.310640421 |
| homeostatic | 9dpa | 4579.522072 | 4080.640547 | 4330.08131 | -0.16611332 |
| homeostatic | 9dpa | 17.51402937 | 32.86927341 | 25.19165139 | 0.919558581 |
| homeostatic | 9dpa | 207.1062115 | 106.3242661 | 156.7152388 | -0.962412425 |
| homeostatic | 9dpa | 103.8552671 | 73.7141089 | 88.78468802 | -0.486034855 |
| homeostatic | 9dpa | 47.0294524 | 68.22566246 | 57.62755743 | 0.545318587 |
| homeostatic | 9dpa | 62.37235003 | 50.30205379 | 56.33720191 | -0.315121692 |
| homeostatic | 9dpa | 62.98585559 | 22.53908989 | 42.76247274 | -1.478930406 |
| homeostatic | 9dpa | 50.74261506 | 109.213903 | 79.97825903 | 1.107479072 |
| homeostatic | 9dpa | 4441.292953 | 5274.02429 | 4857.658622 | 0.24818746 |
| homeostatic | 9dpa | 38.53487154 | 29.01332221 | 33.77409687 | -0.394416489 |

| | | | | | |
|---|---|---|---|---|---|
| homeostatic | 9dpa | 71.52542875 | 27.23465596 | 49.38004235 | -1.388384968 |
| homeostatic | 9dpa | 433.1481728 | 544.5361551 | 488.8421639 | 0.330275595 |
| homeostatic | 9dpa | 176.4538089 | 146.2463878 | 161.3500983 | -0.27457227 |
| homeostatic | 9dpa | 329.504577 | 214.5981972 | 272.0513871 | -0.617384979 |
| homeostatic | 9dpa | 126.0465318 | 196.2832373 | 161.1648846 | 0.640613855 |
| homeostatic | 9dpa | 876.0164194 | 780.3950234 | 828.2057214 | -0.166922644 |
| homeostatic | 9dpa | 123.7512761 | 80.79414522 | 102.2727106 | -0.606883418 |
| homeostatic | 9dpa | 206.4834792 | 155.5990024 | 181.0412408 | -0.409156786 |
| homeostatic | 9dpa | 33.47649825 | 24.14367878 | 28.81008852 | -0.487758791 |
| homeostatic | 9dpa | 28.59190827 | 49.43018906 | 39.01104867 | 0.79261958 |
| homeostatic | 9dpa | 5.735794163 | 34.77960366 | 20.25769891 | 2.598507706 |
| homeostatic | 9dpa | 601.2633232 | 538.9841613 | 570.1237422 | -0.155292355 |
| homeostatic | 9dpa | 52.6455168 | 36.46616651 | 44.55584165 | -0.538194593 |
| homeostatic | 9dpa | 130.1007518 | 115.5315514 | 122.8161516 | -0.177689149 |
| homeostatic | 9dpa | 215.8992537 | 255.5216338 | 235.7104438 | 0.237905615 |
| homeostatic | 9dpa | 43.13544735 | 106.951375 | 75.04341116 | 1.30808689 |
| homeostatic | 9dpa | 35.30496194 | 11.66864379 | 23.48680287 | -1.606127821 |
| homeostatic | 9dpa | 22.8307058 | 45.16380739 | 33.99725659 | 0.982520388 |
| homeostatic | 9dpa | 49.12661506 | 17.1073257 | 33.11697038 | -1.519171474 |
| homeostatic | 9dpa | 62.61323464 | 17.69781497 | 40.15552481 | -1.824488301 |
| homeostatic | 9dpa | 90.46324949 | 34.60054153 | 62.53189551 | -1.386049907 |
| homeostatic | 9dpa | 99.54537304 | 53.22469734 | 76.38503519 | -0.898433181 |
| homeostatic | 9dpa | 52.85160796 | 12.64221122 | 32.74690959 | -2.072507511 |
| homeostatic | 9dpa | 36.36363519 | 27.77519931 | 32.06941725 | -0.379678327 |
| homeostatic | 9dpa | 94.15044767 | 108.4846517 | 101.3175497 | 0.206579336 |
| homeostatic | 9dpa | 52.80218857 | 29.71415466 | 41.25817162 | -0.823894067 |
| homeostatic | 9dpa | 40.65657012 | 10.4561388 | 25.55635446 | -1.955207906 |
| homeostatic | 9dpa | 25.51068639 | 40.77385117 | 33.14226878 | 0.680400311 |
| homeostatic | 9dpa | 44.4418691 | 15.90905136 | 30.17546023 | -1.468343699 |
| homeostatic | 9dpa | 249.9599138 | 150.2565191 | 200.1082165 | -0.735262796 |
| homeostatic | 9dpa | 337.6309829 | 301.4439355 | 319.5374592 | -0.167444112 |
| homeostatic | 9dpa | 68.00029412 | 55.27610509 | 61.63819961 | -0.293545462 |
| homeostatic | 9dpa | 127.5230895 | 84.01273909 | 105.7679143 | -0.602221881 |
| homeostatic | 9dpa | 21.75052738 | 35.697406 | 28.72396669 | 0.721114933 |
| homeostatic | 9dpa | 28.08421149 | 37.37823583 | 32.73122366 | 0.41284066 |
| homeostatic | 9dpa | 148.7255086 | 124.2728875 | 136.4991981 | -0.267041237 |
| homeostatic | 9dpa | 74.22609772 | 59.8933419 | 67.05971981 | -0.320670776 |
| homeostatic | 9dpa | 85.64541542 | 54.53784608 | 70.09163075 | -0.653022987 |
| homeostatic | 9dpa | 215.6060592 | 150.1739883 | 182.8900237 | -0.517266978 |
| homeostatic | 9dpa | 1582.67132 | 1398.078089 | 1490.374705 | -0.177668727 |
| homeostatic | 9dpa | 106.4211787 | 140.9782858 | 123.6997323 | 0.399185485 |
| homeostatic | 9dpa | 1894.063145 | 2721.526934 | 2307.79504 | 0.523087027 |
| homeostatic | 9dpa | 149.4429111 | 89.34651054 | 119.3947108 | -0.742993473 |
| homeostatic | 9dpa | 3190.164345 | 3458.861641 | 3324.512993 | 0.117225254 |
| homeostatic | 9dpa | 307.2389938 | 230.2487137 | 268.7438537 | -0.416177862 |

| | | | | | |
|---|---|---|---|---|---|
| homeostatic | 9dpa | 132.6481611 | 50.71125092 | 91.679706 | -1.389764474 |
| homeostatic | 9dpa | 14.51578177 | 38.15569961 | 26.33574069 | 1.398736831 |
| homeostatic | 9dpa | 306.3105053 | 549.3216489 | 427.8160771 | 0.841960096 |
| homeostatic | 9dpa | 191.9626064 | 39.87059388 | 115.9166002 | -2.264286273 |
| homeostatic | 9dpa | 38.58973874 | 73.07522485 | 55.83248179 | 0.917537771 |
| homeostatic | 9dpa | 17.13325587 | 66.86609855 | 41.99967721 | 1.959155437 |
| homeostatic | 9dpa | 13.5112248 | 79.15752107 | 46.33437294 | 2.550408461 |
| homeostatic | 9dpa | 10.79326705 | 28.83571595 | 19.8144915 | 1.419091816 |
| homeostatic | 9dpa | 393.0192961 | 319.7875502 | 356.4034231 | -0.296465653 |
| homeostatic | 9dpa | 616.8216128 | 676.6158268 | 646.7187198 | 0.136360346 |
| homeostatic | 9dpa | 38.77413239 | 28.4687669 | 33.62144964 | -0.453917196 |
| homeostatic | 9dpa | 64.87321041 | 44.98899514 | 54.93110278 | -0.529091013 |
| homeostatic | 9dpa | 36.96284286 | 24.84098445 | 30.90191366 | -0.585625934 |
| homeostatic | 9dpa | 135.6144155 | 30.54794354 | 83.08117954 | -2.151116922 |
| homeostatic | 9dpa | 153.7513692 | 185.1115463 | 169.4314578 | 0.268549738 |
| homeostatic | 9dpa | 107.32277 | 10.39033907 | 58.85655455 | -3.374662624 |
| homeostatic | 9dpa | 112.2223692 | 183.0039452 | 147.6131572 | 0.704416472 |
| homeostatic | 9dpa | 80.12274625 | 115.2152042 | 97.6689752 | 0.518241264 |
| homeostatic | 9dpa | 555.9934 | 656.8084894 | 606.4009447 | 0.242279913 |
| homeostatic | 9dpa | 221.767404 | 330.9604241 | 276.363914 | 0.577191582 |
| homeostatic | 9dpa | 8.495763376 | 30.97887277 | 19.73731807 | 1.865333731 |
| homeostatic | 9dpa | 48.95983828 | 96.49588383 | 72.72786105 | 0.979584638 |
| homeostatic | 9dpa | 16.69748183 | 46.2628179 | 31.48014986 | 1.470762492 |
| homeostatic | 9dpa | 535.7586936 | 985.7545409 | 760.7566172 | 0.879752787 |
| homeostatic | 9dpa | 27.24018698 | 10.81365818 | 19.02692258 | -1.328981995 |
| homeostatic | 9dpa | 80.8261631 | 94.95779049 | 87.8919768 | 0.238849872 |
| homeostatic | 9dpa | 27.09848282 | 35.94080875 | 31.51964579 | 0.403542775 |
| homeostatic | 9dpa | 143.0217452 | 304.377742 | 223.6997436 | 1.088269974 |
| homeostatic | 9dpa | 200.6842002 | 251.5958484 | 226.1400243 | 0.3246892 |
| homeostatic | 9dpa | 194.2580846 | 140.1327798 | 167.1954322 | -0.474948156 |
| homeostatic | 9dpa | 39.33171647 | 71.56661098 | 55.44916373 | 0.869803069 |
| homeostatic | 9dpa | 165.8949286 | 203.7739217 | 184.8344252 | 0.29543024 |
| homeostatic | 9dpa | 9537.961694 | 10011.13521 | 9774.548453 | 0.069568905 |
| homeostatic | 9dpa | 1882.189048 | 2384.442609 | 2133.315829 | 0.341040616 |
| homeostatic | 9dpa | 1436.226333 | 1695.974759 | 1566.100546 | 0.240374131 |
| homeostatic | 9dpa | 72.27044971 | 51.89370575 | 62.08207773 | -0.484510187 |
| homeostatic | 9dpa | 391.0184638 | 359.8420613 | 375.4302626 | -0.129079824 |
| homeostatic | 9dpa | 188.0434834 | 118.9065493 | 153.4750164 | -0.660818516 |
| homeostatic | 9dpa | 216.4801332 | 176.6734613 | 196.5767973 | -0.297741652 |
| homeostatic | 9dpa | 76.40349648 | 61.06472085 | 68.73410867 | -0.317236769 |
| homeostatic | 9dpa | 255.3690626 | 148.6148041 | 201.9919334 | -0.782512701 |
| homeostatic | 9dpa | 442.8698598 | 393.9625518 | 418.4162058 | -0.164225336 |
| homeostatic | 9dpa | 727.322639 | 657.6878703 | 692.5052547 | -0.143599445 |
| homeostatic | 9dpa | 298.1621141 | 378.1989377 | 338.1805259 | 0.341764438 |
| homeostatic | 9dpa | 57.86989138 | 48.32206224 | 53.09597681 | -0.270736077 |

| | | | | | |
|---|---|---|---|---|---|
| homeostatic | 9dpa | 17.42818912 | 36.12980763 | 26.77899838 | 1.059959711 |
| homeostatic | 9dpa | 533.3755106 | 453.6130297 | 493.4942702 | -0.236400979 |
| homeostatic | 9dpa | 52.50837713 | 32.23067395 | 42.36952554 | -0.710152646 |
| homeostatic | 9dpa | 27.01321117 | 45.96040369 | 36.48680743 | 0.763755802 |
| homeostatic | 9dpa | 20.93219965 | 42.23163471 | 31.58191718 | 1.007677247 |
| homeostatic | 9dpa | 121.8358186 | 96.889061 | 109.3624398 | -0.324600256 |
| homeostatic | 9dpa | 265.0135454 | 82.76406957 | 173.8888075 | -1.678081527 |
| homeostatic | 9dpa | 20.51183442 | 32.45878569 | 26.48531005 | 0.657115381 |
| homeostatic | 9dpa | 13.09929576 | 52.70389939 | 32.90159757 | 2.008725763 |
| homeostatic | 9dpa | 19.7800282 | 34.56392438 | 27.17197629 | 0.806340265 |
| homeostatic | 9dpa | 63.79517313 | 49.42637727 | 56.6107752 | -0.378550281 |
| homeostatic | 9dpa | 137.6617102 | 81.21456976 | 109.43814 | -0.764857648 |
| homeostatic | 9dpa | 182.3726838 | 360.4518235 | 271.4122536 | 0.98272245 |
| homeostatic | 9dpa | 35.21474776 | 50.95529088 | 43.08501932 | 0.53917593 |
| homeostatic | 9dpa | 114.9360159 | 175.2730305 | 145.1045232 | 0.608454995 |
| homeostatic | 9dpa | 356.9290768 | 418.4558777 | 387.6924772 | 0.229577986 |
| homeostatic | 9dpa | 100.9009256 | 70.02786159 | 85.46439361 | -0.51728718 |
| homeostatic | 9dpa | 84.94415035 | 29.91909284 | 57.4316216 | -1.507449319 |
| homeostatic | 9dpa | 116.7850787 | 82.24917128 | 99.51712499 | -0.501226718 |
| homeostatic | 9dpa | 124.6270831 | 68.79140592 | 96.7092445 | -0.857272202 |
| homeostatic | 9dpa | 161.8835748 | 143.8501219 | 152.8668483 | -0.166133632 |
| homeostatic | 9dpa | 3254.875669 | 2870.985746 | 3062.930708 | -0.180691065 |
| homeostatic | 9dpa | 38.38316813 | 21.47055615 | 29.92686214 | -0.844440588 |
| homeostatic | 9dpa | 153.0447194 | 196.7707912 | 174.9077553 | 0.35890953 |
| homeostatic | 9dpa | 2801.604416 | 2553.218562 | 2677.411489 | -0.134770996 |
| homeostatic | 9dpa | 209.8790296 | 125.3947873 | 167.6369085 | -0.742891915 |
| homeostatic | 9dpa | 889.5721702 | 1075.926053 | 982.7491117 | 0.27362904 |
| homeostatic | 9dpa | 880.3789867 | 819.5970678 | 849.9880273 | -0.103910434 |
| homeostatic | 9dpa | 27.73209699 | 15.66807342 | 21.70008521 | -0.819054941 |
| homeostatic | 9dpa | 2544.314951 | 2354.78193 | 2449.54844 | -0.11141974 |
| homeostatic | 9dpa | 137.2956711 | 21.57785071 | 79.4367609 | -2.667554362 |
| homeostatic | 9dpa | 5496.996373 | 4458.111266 | 4977.55382 | -0.302254221 |
| homeostatic | 9dpa | 475.2762098 | 423.866709 | 449.5714594 | -0.160503788 |
| homeostatic | 9dpa | 33.27400473 | 23.17391268 | 28.22395871 | -0.528711088 |
| homeostatic | 9dpa | 565.6206451 | 618.1848961 | 591.9027706 | 0.129687434 |
| homeostatic | 9dpa | 35.28835878 | 61.13381607 | 48.21108742 | 0.799729485 |
| homeostatic | 9dpa | 326.8866198 | 301.7022227 | 314.2944212 | -0.121089089 |
| homeostatic | 9dpa | 540.7682063 | 457.8062905 | 499.2872484 | -0.240279495 |
| homeostatic | 9dpa | 35.98721848 | 55.23268297 | 45.60995072 | 0.618466406 |
| homeostatic | 9dpa | 476.8613823 | 296.6003901 | 386.7308862 | -0.684743024 |
| homeostatic | 9dpa | 93.68509868 | 64.36870326 | 79.02690097 | -0.542726439 |
| homeostatic | 9dpa | 32.88717626 | 3.299517222 | 18.09334674 | -3.321595007 |
| homeostatic | 9dpa | 9739.097309 | 13524.61308 | 11631.85519 | 0.473795864 |
| homeostatic | 9dpa | 110.560791 | 202.4614623 | 156.5111267 | 0.872099832 |
| homeostatic | 9dpa | 2191.749568 | 1950.84065 | 2071.295109 | -0.168333634 |

| | | | | | |
|---|---|---|---|---|---|
| homeostatic | 9dpa | 52826.57577 | 15470.08753 | 34148.33165 | -1.77178247 |
| homeostatic | 9dpa | 15.37822835 | 29.3255463 | 22.35188733 | 0.939802981 |
| homeostatic | 9dpa | 704.6555862 | 800.2927201 | 752.4741531 | 0.181691788 |
| homeostatic | 9dpa | 39.89681179 | 22.27055457 | 31.08368318 | -0.844094851 |
| homeostatic | 9dpa | 76.38934042 | 57.11428144 | 66.75181093 | -0.4084962 |
| homeostatic | 9dpa | 92.04189266 | 36.21850143 | 64.13019704 | -1.340932543 |
| homeostatic | 9dpa | 542.1070093 | 500.2958658 | 521.2014375 | -0.112529828 |
| homeostatic | 9dpa | 1524.895176 | 1629.799621 | 1577.347399 | 0.096695398 |
| homeostatic | 9dpa | 45.05443029 | 60.94155012 | 52.9979902 | 0.43273286 |
| homeostatic | 9dpa | 30.59742085 | 55.33891488 | 42.96816786 | 0.850236506 |
| homeostatic | 9dpa | 185.4843571 | 120.7516454 | 153.1180013 | -0.620522494 |
| homeostatic | 9dpa | 66.44450918 | 44.71396662 | 55.5792379 | -0.568048023 |
| homeostatic | 9dpa | 63.96495828 | 34.02337774 | 48.99416801 | -0.911036293 |
| homeostatic | 9dpa | 77.34583384 | 64.94228624 | 71.14406004 | -0.249776299 |
| homeostatic | 9dpa | 130.0766687 | 108.4890473 | 119.282858 | -0.269032759 |
| homeostatic | 9dpa | 93.55100562 | 49.97517071 | 71.76308817 | -0.902802719 |
| homeostatic | 9dpa | 337.7122519 | 186.4320594 | 262.0721557 | -0.858324572 |
| homeostatic | 9dpa | 304.8325513 | 393.4272964 | 349.1299238 | 0.367887564 |
| homeostatic | 9dpa | 106.2473572 | 37.19337436 | 71.72036579 | -1.513566452 |
| homeostatic | 9dpa | 105.9335691 | 81.95249534 | 93.94303223 | -0.369271268 |
| homeostatic | 9dpa | 262.3742021 | 199.4607668 | 230.9174845 | -0.39347544 |
| homeostatic | 9dpa | 112.3330877 | 172.5542303 | 142.443659 | 0.619575186 |
| homeostatic | 9dpa | 1640.563257 | 2766.727219 | 2203.645238 | 0.753783423 |
| homeostatic | 9dpa | 429.2145678 | 483.7167835 | 456.4656757 | 0.167756422 |
| homeostatic | 9dpa | 520.2543954 | 409.4581843 | 464.8562899 | -0.347707773 |
| homeostatic | 9dpa | 76.24172417 | 37.4280312 | 56.83487768 | -1.030063039 |
| homeostatic | 9dpa | 131.0037316 | 76.71373241 | 103.858732 | -0.777443867 |
| homeostatic | 9dpa | 44.13329497 | 74.89010043 | 59.5116977 | 0.760089227 |
| homeostatic | 9dpa | 380.4282939 | 528.9947784 | 454.7115361 | 0.475927316 |
| homeostatic | 9dpa | 75.133112 | 59.41878627 | 67.27594914 | -0.3538937 |
| homeostatic | 9dpa | 67.37847759 | 88.02039446 | 77.69943602 | 0.377569199 |
| homeostatic | 9dpa | 161.2409477 | 196.989548 | 179.1152479 | 0.287801183 |
| homeostatic | 9dpa | 81.65442226 | 96.66173858 | 89.15808042 | 0.249253749 |
| homeostatic | 9dpa | 329.1915914 | 292.4353253 | 310.8134584 | -0.166681039 |
| homeostatic | 9dpa | 32.01231047 | 21.372346 | 26.69232823 | -0.591126658 |
| homeostatic | 9dpa | 72.52900719 | 101.3076572 | 86.9183322 | 0.478986704 |
| homeostatic | 9dpa | 46.05817481 | 28.05282157 | 37.05549819 | -0.72820655 |
| homeostatic | 9dpa | 30.61743555 | 40.48830065 | 35.5528681 | 0.404294171 |
| homeostatic | 9dpa | 158.4002894 | 110.9441415 | 134.6722154 | -0.51076076 |
| homeostatic | 9dpa | 26.59965707 | 77.3381001 | 51.96887858 | 1.542016133 |
| homeostatic | 9dpa | 89.68855551 | 103.9577324 | 96.82314397 | 0.214494946 |
| homeostatic | 9dpa | 102.07285 | 76.1240841 | 89.09846707 | -0.429256067 |
| homeostatic | 9dpa | 719.6417915 | 779.0420456 | 749.3419186 | 0.111252373 |
| homeostatic | 9dpa | 93.54212929 | 73.24720558 | 83.39466744 | -0.356545293 |
| homeostatic | 9dpa | 592.1581095 | 525.3580058 | 558.7580577 | -0.176682694 |

| | | | | | |
|---|---|---|---|---|---|
| homeostatic | 9dpa | 229.7332291 | 74.49534758 | 152.1142883 | -1.623077811 |
| homeostatic | 9dpa | 29.36895297 | 38.09672169 | 33.73283733 | 0.381639028 |
| homeostatic | 9dpa | 216.4308962 | 248.1761345 | 232.3035154 | 0.197485959 |
| homeostatic | 9dpa | 20.96794337 | 44.10099919 | 32.53447128 | 1.065478919 |
| homeostatic | 9dpa | 13132.75161 | 12469.40486 | 12801.07824 | -0.074827754 |
| homeostatic | 9dpa | 11985.47115 | 8295.49337 | 10140.48226 | -0.530941113 |
| homeostatic | 9dpa | 45.21764921 | 35.88743824 | 40.55254373 | -0.334196413 |
| homeostatic | 9dpa | 954.6106496 | 1548.936092 | 1251.773371 | 0.698581277 |
| homeostatic | 9dpa | 64.43085443 | 51.40623896 | 57.9185467 | -0.317774634 |
| homeostatic | 9dpa | 17.15041136 | 34.15069794 | 25.65055465 | 0.987096857 |
| homeostatic | 9dpa | 60.59043652 | 77.80264426 | 69.19654039 | 0.35747515 |
| homeostatic | 9dpa | 284.0049686 | 319.8773905 | 301.9411796 | 0.171653665 |
| homeostatic | 9dpa | 34.16673644 | 44.48775122 | 39.32724383 | 0.381061389 |
| homeostatic | 9dpa | 29.13617192 | 44.10839461 | 36.62228327 | 0.598143763 |
| homeostatic | 9dpa | 85.68493132 | 53.74048046 | 69.71270589 | -0.6700936 |
| homeostatic | 9dpa | 119.0589755 | 138.5997685 | 128.829372 | 0.214046923 |
| homeostatic | 9dpa | 25.67162902 | 56.07749015 | 40.87455959 | 1.122232107 |
| homeostatic | 9dpa | 25895.08028 | 28308.72463 | 27101.90246 | 0.128611714 |
| homeostatic | 9dpa | 43.25799653 | 16.04139911 | 29.64969782 | -1.423916192 |
| homeostatic | 9dpa | 208.4803732 | 73.19172013 | 140.8360467 | -1.507406062 |
| homeostatic | 9dpa | 590.4204612 | 530.5634182 | 560.4919397 | -0.152181688 |
| homeostatic | 9dpa | 207.7950977 | 76.80989257 | 142.3024952 | -1.433203343 |
| homeostatic | 9dpa | 722.5754612 | 875.52964 | 799.0525506 | 0.277488699 |
| homeostatic | 9dpa | 66.46693618 | 49.64746196 | 58.05719907 | -0.431330451 |
| homeostatic | 9dpa | 368.0760723 | 282.0403096 | 325.0581909 | -0.383391548 |
| homeostatic | 9dpa | 186.7249318 | 211.3492478 | 199.0370898 | 0.176150392 |
| homeostatic | 9dpa | 113.0521961 | 128.3426409 | 120.6974185 | 0.18788546 |
| homeostatic | 9dpa | 169.6867273 | 153.6074879 | 161.6471076 | -0.1501093 |
| homeostatic | 9dpa | 143.6945169 | 178.5970112 | 161.145764 | 0.317172902 |
| homeostatic | 9dpa | 21.08150832 | 41.1300584 | 31.10578336 | 0.971897671 |
| homeostatic | 9dpa | 106.7690273 | 176.8192201 | 141.7941237 | 0.727330397 |
| homeostatic | 9dpa | 119.9222901 | 47.53405352 | 83.72817182 | -1.334143853 |
| homeostatic | 9dpa | 145.5260971 | 168.8582991 | 157.1921981 | 0.20903616 |
| homeostatic | 9dpa | 63.67865862 | 46.53909037 | 55.1088745 | -0.453553347 |
| homeostatic | 9dpa | 57.0573345 | 71.79306744 | 64.42520097 | 0.330917141 |
| homeostatic | 9dpa | 699.9931242 | 818.5751622 | 759.2841432 | 0.227833827 |
| homeostatic | 9dpa | 37.23339184 | 8.900984597 | 23.06718822 | -2.053918606 |
| homeostatic | 9dpa | 330.0771109 | 292.3580744 | 311.2175926 | -0.180588273 |
| homeostatic | 9dpa | 48.57604981 | 80.91176092 | 64.74390537 | 0.729524106 |
| homeostatic | 9dpa | 63.62356923 | 6.678663661 | 35.15111644 | -3.24085819 |
| homeostatic | 9dpa | 123.7858846 | 168.110078 | 145.9479813 | 0.440025702 |
| homeostatic | 9dpa | 35.26592743 | 52.43141082 | 43.84866913 | 0.578162693 |
| homeostatic | 9dpa | 14.30008139 | 54.31435316 | 34.30721727 | 1.922022185 |
| homeostatic | 9dpa | 53.20366381 | 27.90971247 | 40.55668814 | -0.930395297 |
| homeostatic | 9dpa | 61.06143473 | 111.5802873 | 86.320861 | 0.869393739 |

| | | | | | |
|---|---|---|---|---|---|
| homeostatic | 9dpa | 14.82251466 | 53.20816992 | 34.01534229 | 1.843129828 |
| homeostatic | 9dpa | 150.5609021 | 104.9568845 | 127.7588933 | -0.517038361 |
| homeostatic | 9dpa | 42.1854123 | 33.06465435 | 37.62503333 | -0.359464708 |
| homeostatic | 9dpa | 32.8907769 | 8.646776544 | 20.76877672 | -1.919703888 |
| homeostatic | 9dpa | 135.7789357 | 96.7954982 | 116.2872169 | -0.486930491 |
| homeostatic | 9dpa | 1768.225203 | 2058.254012 | 1913.239607 | 0.220037479 |
| homeostatic | 9dpa | 11.4418937 | 43.46825213 | 27.45507292 | 1.921833588 |
| homeostatic | 9dpa | 166.4179327 | 146.5181865 | 156.4680596 | -0.185803434 |
| homeostatic | 9dpa | 205.6837912 | 236.5453594 | 221.1145753 | 0.196230077 |
| homeostatic | 9dpa | 418.3229709 | 515.3246669 | 466.8238189 | 0.30319442 |
| homeostatic | 9dpa | 38.97755015 | 66.66518645 | 52.8213683 | 0.775808426 |
| homeostatic | 9dpa | 428.6144345 | 652.9475945 | 540.7810145 | 0.607987696 |
| homeostatic | 9dpa | 23.81673849 | 43.65614045 | 33.73643947 | 0.886219425 |
| homeostatic | 9dpa | 148.876886 | 129.0750096 | 138.9759478 | -0.215607891 |
| homeostatic | 9dpa | 8.574431124 | 85.91293787 | 47.2436845 | 3.324430723 |
| homeostatic | 9dpa | 34.79755446 | 49.06443742 | 41.93099594 | 0.510436365 |
| homeostatic | 9dpa | 23.90383148 | 39.00412682 | 31.45397915 | 0.703878222 |
| homeostatic | 9dpa | 321.7926856 | 403.3641892 | 362.5784374 | 0.327790842 |
| homeostatic | 9dpa | 17051.39563 | 19532.08445 | 18291.74004 | 0.196049004 |
| homeostatic | 9dpa | 416.8344938 | 452.2136473 | 434.5240705 | 0.115444517 |
| homeostatic | 9dpa | 44.67520302 | 32.25522896 | 38.46521599 | -0.469963007 |
| homeostatic | 9dpa | 24.39743719 | 64.91618127 | 44.65680923 | 1.414646206 |
| homeostatic | 9dpa | 22.82548341 | 3.620013886 | 13.22274865 | -2.648887349 |
| homeostatic | 9dpa | 90.22793003 | 109.4730371 | 99.85048356 | 0.272496171 |
| homeostatic | 9dpa | 64.17814422 | 45.81835961 | 54.99825192 | -0.487567216 |
| homeostatic | 9dpa | 47.3550877 | 79.32021503 | 63.33765137 | 0.745933785 |
| homeostatic | 9dpa | 351.9366537 | 172.0062584 | 261.971456 | -1.03281855 |
| homeostatic | 9dpa | 30.18177336 | 21.26458861 | 25.72318098 | -0.49221645 |
| homeostatic | 9dpa | 148.7845259 | 15.19395983 | 81.98924289 | -3.286855594 |
| homeostatic | 9dpa | 39.92827312 | 22.88659638 | 31.40743475 | -0.790110851 |
| homeostatic | 9dpa | 60.17761385 | 47.95851942 | 54.06806663 | -0.3199926 |
| homeostatic | 9dpa | 96.41947797 | 67.48254987 | 81.95101392 | -0.520241402 |
| homeostatic | 9dpa | 65.08999688 | 14.8269303 | 39.95846359 | -2.126482639 |
| homeostatic | 9dpa | 268.016401 | 227.5561841 | 247.7862925 | -0.23093719 |
| homeostatic | 9dpa | 35.25519586 | 47.27397199 | 41.26458392 | 0.429558192 |
| homeostatic | 9dpa | 254.2702246 | 280.5411883 | 267.4057064 | 0.146711811 |
| homeostatic | 9dpa | 52.5634873 | 14.41779772 | 33.49064251 | -1.859271153 |
| homeostatic | 9dpa | 717.8534712 | 520.5630584 | 619.2082648 | -0.462754309 |
| homeostatic | 9dpa | 812.9773345 | 603.6431011 | 708.3102178 | -0.429396147 |
| homeostatic | 9dpa | 46.56135631 | 37.25608399 | 41.90872015 | -0.318104113 |
| homeostatic | 9dpa | 250.3825551 | 269.678269 | 260.030412 | 0.109592065 |
| homeostatic | 9dpa | 133.133543 | 174.789051 | 153.961297 | 0.39359523 |
| homeostatic | 9dpa | 31.60954858 | 40.69249818 | 36.15102338 | 0.348012485 |
| homeostatic | 9dpa | 33.50659716 | 21.2120746 | 27.35933588 | -0.666828433 |
| homeostatic | 9dpa | 80.24404269 | 28.77990903 | 54.51197586 | -1.485694498 |

| | | | | | |
|---|---|---|---|---|---|
| homeostatic | 9dpa | 65.33704226 | 46.51850443 | 55.92777334 | -0.49972562 |
| homeostatic | 9dpa | 156.8851515 | 139.9814857 | 148.4333186 | -0.167842249 |
| homeostatic | 9dpa | 8.346411154 | 48.25624668 | 28.30132892 | 2.53502802 |
| homeostatic | 9dpa | 1419.948471 | 1201.547151 | 1310.747811 | -0.241917495 |
| homeostatic | 9dpa | 219.0373975 | 197.5000581 | 208.2687278 | -0.15279809 |
| homeostatic | 9dpa | 31.36949194 | 18.80867187 | 25.0890819 | -0.754314856 |
| homeostatic | 9dpa | 19.2100258 | 48.2174419 | 33.71373385 | 1.324414829 |
| homeostatic | 9dpa | 663.8064098 | 712.7513063 | 688.2788581 | 0.104132656 |
| homeostatic | 9dpa | 188.54708 | 69.17115717 | 128.8591186 | -1.449142204 |
| homeostatic | 9dpa | 105.4361629 | 80.05447269 | 92.74531778 | -0.392843709 |
| homeostatic | 9dpa | 47.36647041 | 32.39749116 | 39.88198078 | -0.560525528 |
| homeostatic | 9dpa | 190.2250286 | 217.7785712 | 204.0017999 | 0.1936721 |
| homeostatic | 9dpa | 45.57125218 | 65.75256671 | 55.66190945 | 0.538029975 |
| homeostatic | 9dpa | 65.19208981 | 11.33958955 | 38.26583968 | -2.522770418 |
| homeostatic | 9dpa | 2.496008943 | 24.71019936 | 13.60310415 | 3.313643857 |
| homeostatic | 9dpa | 3341.189895 | 3625.866364 | 3483.528129 | 0.118179262 |
| homeostatic | 9dpa | 41.56938046 | 28.99601082 | 35.28269564 | -0.528680619 |
| homeostatic | 9dpa | 456.3389746 | 564.8397924 | 510.5893835 | 0.308207281 |
| homeostatic | 9dpa | 24.26338633 | 33.16755445 | 28.71547039 | 0.448466175 |
| homeostatic | 9dpa | 212.8519803 | 181.891505 | 197.3717427 | -0.226909586 |
| homeostatic | 9dpa | 101.1743233 | 76.99364309 | 89.08398321 | -0.398016856 |
| homeostatic | 9dpa | 97.90932349 | 82.26380198 | 90.08656274 | -0.256053477 |
| homeostatic | 9dpa | 5198.757052 | 5717.325486 | 5458.041269 | 0.13732832 |
| homeostatic | 9dpa | 31.80067123 | 90.10417087 | 60.95242105 | 1.503968851 |
| homeostatic | 9dpa | 126.7149117 | 174.7650026 | 150.7399571 | 0.464220759 |
| homeostatic | 9dpa | 143.8311529 | 201.1657554 | 172.4984542 | 0.487129157 |
| homeostatic | 9dpa | 132.7265217 | 109.9889512 | 121.3577364 | -0.27352282 |
| homeostatic | 9dpa | 312.5583844 | 462.4347264 | 387.4965554 | 0.565110478 |
| homeostatic | 9dpa | 15.94834061 | 29.28664126 | 22.61749094 | 0.874025492 |
| homeostatic | 9dpa | 109.3478701 | 59.89674378 | 84.62230695 | -0.873013684 |
| homeostatic | 9dpa | 86.41307143 | 67.13469993 | 76.77388568 | -0.352030001 |
| homeostatic | 9dpa | 563.8075695 | 609.2811184 | 586.544344 | 0.113610991 |
| homeostatic | 9dpa | 137.6113198 | 115.8695019 | 126.7404108 | -0.25118489 |
| homeostatic | 9dpa | 11.96318932 | 76.28241133 | 44.12280032 | 2.674198388 |
| homeostatic | 9dpa | 48.91188772 | 78.35467984 | 63.63328378 | 0.676076441 |
| homeostatic | 9dpa | 48.91188772 | 78.35467984 | 63.63328378 | 0.676076441 |
| homeostatic | 9dpa | 48.91188772 | 78.35467984 | 63.63328378 | 0.676076441 |
| homeostatic | 9dpa | 1053.714201 | 1149.673385 | 1101.693793 | 0.126924995 |
| homeostatic | 9dpa | 45.58131208 | 18.53900899 | 32.06016053 | -1.293568629 |
| homeostatic | 9dpa | 84.4215287 | 100.7538007 | 92.58766469 | 0.258888391 |
| homeostatic | 9dpa | 508.4096203 | 566.1484152 | 537.2790178 | 0.15736363 |
| homeostatic | 9dpa | 108.9631454 | 80.0819974 | 94.5225714 | -0.437626913 |
| homeostatic | 9dpa | 107.8504768 | 88.12605675 | 97.98826677 | -0.286800507 |
| homeostatic | 9dpa | 101.6848196 | 129.6731779 | 115.6789987 | 0.35148679 |
| homeostatic | 9dpa | 1313.758147 | 1088.703545 | 1201.230846 | -0.270710485 |

| | | | | | |
|---|---|---|---|---|---|
| homeostatic | 9dpa | 74.51949151 | 63.02105831 | 68.77027491 | -0.250586415 |
| homeostatic | 9dpa | 33.41328523 | 96.40677153 | 64.91002838 | 1.526410028 |
| homeostatic | 9dpa | 22.2711671 | 36.93438992 | 29.60277851 | 0.713137132 |
| homeostatic | 9dpa | 8.314599878 | 82.78731436 | 45.55095712 | 3.315151755 |
| homeostatic | 9dpa | 47.31893147 | 38.63847945 | 42.97870546 | -0.292443586 |
| homeostatic | 9dpa | 37.16257792 | 13.40086843 | 25.28172317 | -1.468837214 |
| homeostatic | 9dpa | 1169.288722 | 1088.057473 | 1128.673098 | -0.103046664 |
| homeostatic | 9dpa | 75.41273881 | 47.91415819 | 61.6634485 | -0.658741192 |
| homeostatic | 9dpa | 42.17304608 | 19.26321558 | 30.71813083 | -1.128070073 |
| homeostatic | 9dpa | 62.18946304 | 89.27756527 | 75.73351416 | 0.52676425 |
| homeostatic | 9dpa | 24.1915087 | 53.03016314 | 38.61083592 | 1.132129741 |
| homeostatic | 9dpa | 105.8985636 | 170.574203 | 138.2363833 | 0.688908419 |
| homeostatic | 9dpa | 131.319965 | 88.00395445 | 109.6619597 | -0.583282666 |
| homeostatic | 9dpa | 70.1520036 | 39.50559991 | 54.82880176 | -0.828151648 |
| homeostatic | 9dpa | 74.56470221 | 89.94445206 | 82.25457713 | 0.278507221 |
| homeostatic | 9dpa | 39.21713274 | 60.77188017 | 49.99450646 | 0.628770978 |
| homeostatic | 9dpa | 262.4494325 | 295.5578659 | 279.0036492 | 0.168250738 |
| homeostatic | 9dpa | 1068.983221 | 975.150114 | 1022.066667 | -0.132762912 |
| homeostatic | 9dpa | 165.4815389 | 132.9235409 | 149.2025399 | -0.323783854 |
| homeostatic | 9dpa | 657.027955 | 504.6221648 | 580.8250599 | -0.380029576 |
| homeostatic | 9dpa | 49.85373201 | 136.5235308 | 93.18863143 | 1.451890732 |
| homeostatic | 9dpa | 600.5225385 | 507.2040486 | 553.8632936 | -0.246258561 |
| homeostatic | 9dpa | 1103.611492 | 964.1429389 | 1033.877215 | -0.196351927 |
| homeostatic | 9dpa | 6643.341541 | 8485.778618 | 7564.560079 | 0.353088226 |
| homeostatic | 9dpa | 93.05796109 | 9.685899405 | 51.37193025 | -3.263693183 |
| homeostatic | 9dpa | 93.98236877 | 62.63194018 | 78.30715447 | -0.587674794 |
| homeostatic | 9dpa | 559.6608413 | 847.7766653 | 703.7187533 | 0.599128986 |
| homeostatic | 9dpa | 3821.203505 | 4200.299973 | 4010.751739 | 0.137003857 |
| homeostatic | 9dpa | 88.51403436 | 68.82096825 | 78.66750131 | -0.369178008 |
| homeostatic | 9dpa | 37.38322518 | 23.993591 | 30.68840809 | -0.636674635 |
| homeostatic | 9dpa | 5070.492253 | 4336.902245 | 4703.697249 | -0.225163263 |
| homeostatic | 9dpa | 63.81313123 | 38.50001022 | 51.15657073 | -0.721337691 |
| homeostatic | 9dpa | 449.4354154 | 484.3675391 | 466.9014772 | 0.105440946 |
| homeostatic | 9dpa | 1339.033912 | 1558.838822 | 1448.936367 | 0.219655554 |
| homeostatic | 9dpa | 35.10124581 | 21.60924266 | 28.35524424 | -0.703637622 |
| homeostatic | 9dpa | 46.63351936 | 37.40623272 | 42.01987604 | -0.314790458 |
| homeostatic | 9dpa | 103.5343097 | 73.36539893 | 88.44985429 | -0.498146651 |
| homeostatic | 9dpa | 47.82681976 | 34.9592084 | 41.39301408 | -0.458441849 |
| homeostatic | 9dpa | 75.07008501 | 61.25090169 | 68.16049335 | -0.28786254 |
| homeostatic | 9dpa | 93.61571253 | 78.51905739 | 86.06738496 | -0.255416125 |
| homeostatic | 9dpa | 30.01125542 | 56.72199303 | 43.36662422 | 0.918025169 |
| homeostatic | 9dpa | 77.61865288 | 96.93512947 | 87.27689118 | 0.323596379 |
| homeostatic | 9dpa | 285.1220654 | 251.3254476 | 268.2237565 | -0.191148562 |
| homeostatic | 9dpa | 180.2680617 | 289.1815375 | 234.7247996 | 0.684319014 |
| homeostatic | 9dpa | 66.334961 | 53.66831749 | 60.00163925 | -0.303426597 |

| | | | | | |
|---|---|---|---|---|---|
| homeostatic | 9dpa | 11.57570448 | 26.54562028 | 19.06066238 | 1.19812415 |
| homeostatic | 9dpa | 6793.245812 | 7348.54035 | 7070.893081 | 0.113075811 |
| homeostatic | 9dpa | 202.0727993 | 166.6374776 | 184.3551384 | -0.279497911 |
| homeostatic | 9dpa | 44.65937945 | 34.0111784 | 39.33527893 | -0.386417268 |
| homeostatic | 9dpa | 5121.200634 | 4411.893742 | 4766.547188 | -0.215202479 |
| homeostatic | 9dpa | 1158.995756 | 1220.269732 | 1189.632744 | 0.078304029 |
| homeostatic | 9dpa | 49.12150421 | 12.97546682 | 31.04848552 | -1.910357277 |
| homeostatic | 9dpa | 32.75303657 | 2.705056762 | 17.72904667 | -3.600873065 |
| homeostatic | 9dpa | 71.76744813 | 47.96047277 | 59.86396045 | -0.580157858 |
| homeostatic | 9dpa | 591.854598 | 461.2884486 | 526.5715233 | -0.359106625 |
| homeostatic | 9dpa | 498.2609877 | 555.5945494 | 526.9277686 | 0.159634691 |
| homeostatic | 9dpa | 85.84413839 | 45.25667042 | 65.5504044 | -0.915149174 |
| homeostatic | 9dpa | 209.0185814 | 137.1864404 | 173.1025109 | -0.611582986 |
| homeostatic | 9dpa | 36.81764068 | 14.01607792 | 25.4168593 | -1.404128716 |
| homeostatic | 9dpa | 6.933358174 | 66.23102357 | 36.58219087 | 3.258691245 |
| homeostatic | 9dpa | 99.47024482 | 82.32640653 | 90.89832568 | -0.276041345 |
| homeostatic | 9dpa | 105.3480586 | 71.15173107 | 88.24989483 | -0.557805513 |
| homeostatic | 9dpa | 128.2828755 | 171.695661 | 149.9892682 | 0.422995911 |
| homeostatic | 9dpa | 119.687527 | 70.70239785 | 95.19496243 | -0.756271153 |
| homeostatic | 9dpa | 194.1112983 | 160.3625849 | 177.2369416 | -0.267310673 |
| homeostatic | 9dpa | 20.41313201 | 30.05761595 | 25.23537398 | 0.557178333 |
| homeostatic | 9dpa | 88.45168629 | 69.17286056 | 78.81227342 | -0.350728567 |
| homeostatic | 9dpa | 194.1708749 | 242.3793026 | 218.2750888 | 0.325181678 |
| homeostatic | 9dpa | 223.8283131 | 283.8206577 | 253.8244854 | 0.342654544 |
| homeostatic | 9dpa | 674.898022 | 520.9296232 | 597.9138226 | -0.374669064 |
| homeostatic | 9dpa | 4686.125227 | 5116.163324 | 4901.144275 | 0.126319248 |
| homeostatic | 9dpa | 604.2547568 | 666.8084092 | 635.531583 | 0.143752444 |
| homeostatic | 9dpa | 35.54130972 | 20.31165296 | 27.92648134 | -0.790685882 |
| homeostatic | 9dpa | 111.6300089 | 79.29618269 | 95.46309577 | -0.494660384 |
| homeostatic | 9dpa | 41.48446068 | 70.45917844 | 55.97181956 | 0.763300544 |
| homeostatic | 9dpa | 557.130234 | 396.0167665 | 476.5735003 | -0.493465411 |
| homeostatic | 9dpa | 77.44317842 | 130.0867188 | 103.7649486 | 0.750024276 |
| homeostatic | 9dpa | 660.5898964 | 548.974408 | 604.7821522 | -0.26828138 |
| homeostatic | 9dpa | 493.6628156 | 543.616345 | 518.6395803 | 0.140751035 |
| homeostatic | 9dpa | 53.01902484 | 72.54626634 | 62.78264559 | 0.446419927 |
| homeostatic | 9dpa | 152.7744551 | 77.21066288 | 114.992559 | -0.984413257 |
| homeostatic | 9dpa | 71.72436078 | 50.49150265 | 61.10793172 | -0.495797657 |
| homeostatic | 9dpa | 106.9157736 | 210.1307692 | 158.5232714 | 0.972942043 |
| homeostatic | 9dpa | 39.17700414 | 13.60174998 | 26.38937706 | -1.529563006 |
| homeostatic | 9dpa | 499.1676211 | 246.8403884 | 373.0040047 | -1.016652399 |
| homeostatic | 9dpa | 43.28515941 | 11.2933598 | 27.2892596 | -1.925453165 |
| homeostatic | 9dpa | 1319.644779 | 1561.72212 | 1440.68345 | 0.243877421 |
| homeostatic | 9dpa | 2232.994668 | 1537.986111 | 1885.49039 | -0.537633015 |
| homeostatic | 9dpa | 1.112854821 | 23.49510346 | 12.30397914 | 4.40756251 |
| homeostatic | 9dpa | 12470.55165 | 11846.12468 | 12158.33816 | -0.074327161 |

| | | | | | |
|---|---|---|---|---|---|
| homeostatic | 9dpa | 11.84064826 | 25.8831445 | 18.86189638 | 1.12241387 |
| homeostatic | 9dpa | 63.04953983 | 33.92478115 | 48.48716049 | -0.895025718 |
| homeostatic | 9dpa | 771.2122695 | 868.8375239 | 820.0248967 | 0.172511076 |
| homeostatic | 9dpa | 23.68375039 | 8.782190625 | 16.23297051 | -1.426507913 |
| homeostatic | 9dpa | 825.7870863 | 931.9477186 | 878.8674024 | 0.173804099 |
| homeostatic | 9dpa | 13775.41008 | 12189.13599 | 12982.27303 | -0.176447176 |
| homeostatic | 9dpa | 72.80840865 | 53.20054462 | 63.00447663 | -0.456673542 |
| homeostatic | 9dpa | 484.2153915 | 532.9909886 | 508.60319 | 0.133464463 |
| homeostatic | 9dpa | 293.8418544 | 243.9617779 | 268.9018161 | -0.267271818 |
| homeostatic | 9dpa | 427.6851981 | 355.991417 | 391.8383076 | -0.263921114 |
| homeostatic | 9dpa | 21.72643947 | 47.0167655 | 34.37160249 | 1.114088334 |
| homeostatic | 9dpa | 194.5965107 | 230.0124528 | 212.3044818 | 0.244903971 |
| homeostatic | 9dpa | 72.13741411 | 24.29520102 | 48.21630756 | -1.567971605 |
| homeostatic | 9dpa | 17.33091938 | 33.50810305 | 25.41951121 | 0.957976411 |
| homeostatic | 9dpa | 30.09032745 | 57.88602597 | 43.98817671 | 0.942761566 |
| homeostatic | 9dpa | 16.32966787 | 43.48004156 | 29.90485471 | 1.414013202 |
| homeostatic | 9dpa | 52.96084494 | 41.06511164 | 47.01297829 | -0.376404215 |
| homeostatic | 9dpa | 85.88293057 | 53.25077161 | 69.56685109 | -0.692826304 |
| homeostatic | 9dpa | 14.06179776 | 36.21524742 | 25.13852259 | 1.357257002 |
| homeostatic | 9dpa | 55.48064018 | 31.56263583 | 43.52163801 | -0.806687971 |
| homeostatic | 9dpa | 43.71033122 | 27.24862973 | 35.47948047 | -0.688620418 |
| homeostatic | 9dpa | 41.26887434 | 25.87759988 | 33.57323711 | -0.687945975 |
| homeostatic | 9dpa | 4233.749145 | 3474.526369 | 3854.137757 | -0.285124508 |
| homeostatic | 9dpa | 260.5087763 | 330.4436779 | 295.4762271 | 0.339804841 |
| homeostatic | 9dpa | 196.7817442 | 270.2911228 | 233.5364335 | 0.459234648 |
| homeostatic | 9dpa | 269.1178398 | 232.00335 | 250.5605949 | -0.210713429 |
| homeostatic | 9dpa | 3433.752001 | 3115.341131 | 3274.546566 | -0.140358404 |
| homeostatic | 9dpa | 27.92232891 | 15.39545572 | 21.65889231 | -0.856445954 |
| homeostatic | 9dpa | 268.6764702 | 308.5036222 | 288.5900462 | 0.203230143 |
| homeostatic | 9dpa | 124.1035302 | 82.87241812 | 103.4879742 | -0.578954936 |
| homeostatic | 9dpa | 34.37786814 | 85.89760952 | 60.13773883 | 1.321079168 |
| homeostatic | 9dpa | 48.98935659 | 65.76035411 | 57.37485535 | 0.424455814 |
| homeostatic | 9dpa | 510.9203607 | 368.4485324 | 439.6844465 | -0.4720721 |
| homeostatic | 9dpa | 722.2087389 | 759.609244 | 740.9089915 | 0.069234017 |
| homeostatic | 9dpa | 3.882680577 | 38.68995063 | 21.28631561 | 3.32089898 |
| homeostatic | 9dpa | 173.2421112 | 150.4583298 | 161.8502205 | -0.19901593 |
| homeostatic | 9dpa | 755.0659485 | 804.2539468 | 779.6599476 | 0.093966914 |
| homeostatic | 9dpa | 692.7772405 | 839.7556471 | 766.2664438 | 0.279038698 |
| homeostatic | 9dpa | 134.7202452 | 178.8438175 | 156.7820314 | 0.405358874 |
| homeostatic | 9dpa | 224.6131302 | 49.90731414 | 137.2602222 | -2.169580349 |
| homeostatic | 9dpa | 63.38046848 | 74.32313768 | 68.85180308 | 0.235394249 |
| homeostatic | 9dpa | 2105.322953 | 2608.543762 | 2356.933358 | 0.308824311 |
| homeostatic | 9dpa | 130.6039543 | 173.895122 | 152.2495382 | 0.407259193 |
| homeostatic | 9dpa | 634.2098787 | 816.9787753 | 725.594327 | 0.364060614 |
| homeostatic | 9dpa | 64.69782024 | 123.797228 | 94.24752411 | 0.933782151 |

| | | | | | |
|---|---|---|---|---|---|
| homeostatic | 9dpa | 325.9523258 | 275.6913595 | 300.8218426 | -0.241780477 |
| homeostatic | 9dpa | 1795.157153 | 2203.68682 | 1999.421986 | 0.296525389 |
| homeostatic | 9dpa | 35.62558973 | 18.48960572 | 27.05759772 | -0.934321866 |
| homeostatic | 9dpa | 2.218674616 | 23.23860468 | 12.72863965 | 3.395609772 |
| homeostatic | 9dpa | 39.21981968 | 22.94550429 | 31.08266198 | -0.787112877 |
| homeostatic | 9dpa | 44.1689008 | 16.83819259 | 30.5035467 | -1.384976707 |
| homeostatic | 9dpa | 3185.3041 | 2597.28669 | 2891.295395 | -0.294493626 |
| homeostatic | 9dpa | 3185.3041 | 2597.28669 | 2891.295395 | -0.294493626 |
| homeostatic | 9dpa | 26.74146543 | 14.82965784 | 20.78556163 | -0.847778368 |
| homeostatic | 9dpa | 83.66829148 | 14.05751757 | 48.86290453 | -2.580759782 |
| homeostatic | 9dpa | 813.6237261 | 1084.962638 | 949.2931823 | 0.415132815 |
| homeostatic | 9dpa | 81.61424575 | 110.9660907 | 96.29016824 | 0.444618969 |
| homeostatic | 9dpa | 52.76166559 | 64.37928379 | 58.57047469 | 0.292145809 |
| homeostatic | 9dpa | 98.00156518 | 73.71004533 | 85.85580526 | -0.402539452 |
| homeostatic | 9dpa | 130.3391429 | 66.83944603 | 98.58929447 | -0.96519491 |
| homeostatic | 9dpa | 131.5792889 | 68.92914703 | 100.254218 | -0.930037952 |
| homeostatic | 9dpa | 97.25868117 | 67.26744531 | 82.26306324 | -0.522286918 |
| homeostatic | 9dpa | 11.1861724 | 40.52339137 | 25.85478188 | 1.859910252 |
| homeostatic | 9dpa | 203.5848858 | 165.2501033 | 184.4174946 | -0.299049128 |
| homeostatic | 9dpa | 50.65358886 | 72.97227237 | 61.81293061 | 0.534930868 |
| homeostatic | 9dpa | 115.7748075 | 102.6288713 | 109.2018394 | -0.181315016 |
| homeostatic | 9dpa | 868.0105939 | 750.9769644 | 809.4937792 | -0.208529651 |
| homeostatic | 9dpa | 3646.184349 | 4624.599027 | 4135.391688 | 0.342770657 |
| homeostatic | 9dpa | 186.4861923 | 101.071452 | 143.7788221 | -0.888325366 |
| homeostatic | 9dpa | 5666.89003 | 5956.669699 | 5811.779865 | 0.072541109 |
| homeostatic | 9dpa | 167.0269886 | 187.8420128 | 177.4345007 | 0.16814528 |
| homeostatic | 9dpa | 298.535117 | 214.7179162 | 256.6265166 | -0.471662443 |
| homeostatic | 9dpa | 57.55968914 | 94.70734487 | 76.133517 | 0.716120826 |
| homeostatic | 9dpa | 42.11620011 | 56.93235756 | 49.52427883 | 0.438376433 |
| homeostatic | 9dpa | 493.6224378 | 619.2436684 | 556.4330531 | 0.325711273 |
| homeostatic | 9dpa | 83.80235224 | 101.8300307 | 92.81619145 | 0.288815123 |
| homeostatic | 9dpa | 3842.966972 | 4532.705276 | 4187.836124 | 0.238161704 |
| homeostatic | 9dpa | 34.77808733 | 24.03374723 | 29.40591728 | -0.55400433 |
| homeostatic | 9dpa | 88.60066797 | 104.1834966 | 96.39208228 | 0.238558645 |
| homeostatic | 9dpa | 566.635525 | 732.6970687 | 649.6662969 | 0.369532073 |
| homeostatic | 9dpa | 60.7646411 | 43.37949384 | 52.07206747 | -0.499536892 |
| homeostatic | 9dpa | 44.25698086 | 33.44681899 | 38.85189992 | -0.407716498 |
| homeostatic | 9dpa | 93.49359059 | 36.22496876 | 64.85927968 | -1.366505472 |
| homeostatic | 9dpa | 56.27918894 | 46.68569396 | 51.48244145 | -0.273841137 |
| homeostatic | 9dpa | 79.22612827 | 49.55861217 | 64.39237022 | -0.678997115 |
| homeostatic | 9dpa | 863.3218119 | 940.7839548 | 902.0528834 | 0.122072351 |
| homeostatic | 9dpa | 33.11277522 | 23.50397311 | 28.30837417 | -0.508137535 |
| homeostatic | 9dpa | 1108.969595 | 1343.81292 | 1226.391258 | 0.278284326 |
| homeostatic | 9dpa | 186.6904798 | 140.5219208 | 163.6062003 | -0.408762633 |
| homeostatic | 9dpa | 571.8559541 | 482.7009348 | 527.2784444 | -0.241579265 |

| | | | | | |
|---|---|---|---|---|---|
| homeostatic | 9dpa | 1615.037744 | 1877.28692 | 1746.162332 | 0.217738105 |
| homeostatic | 9dpa | 129.8911571 | 32.39349855 | 81.14232783 | -2.002931839 |
| homeostatic | 9dpa | 112.9463 | 83.82987904 | 98.38808954 | -0.425976752 |
| homeostatic | 9dpa | 63.47363111 | 77.37338856 | 70.42350984 | 0.296113549 |
| homeostatic | 9dpa | 50.36136857 | 38.66746964 | 44.5144191 | -0.379738681 |
| homeostatic | 9dpa | 492.7147323 | 379.357556 | 436.0361441 | -0.377593222 |
| homeostatic | 9dpa | 11.16778994 | 42.26811129 | 26.71795062 | 1.921743327 |
| homeostatic | 9dpa | 432.6209841 | 811.2310291 | 621.9260066 | 0.907386823 |
| homeostatic | 9dpa | 203.5789711 | 74.70945644 | 139.1442138 | -1.448692259 |
| homeostatic | 9dpa | 100.8314709 | 78.08210032 | 89.45678563 | -0.366304442 |
| homeostatic | 9dpa | 118.2130136 | 29.70882591 | 73.96091978 | -1.995524783 |
| homeostatic | 9dpa | 48.0499233 | 27.65584078 | 37.85288204 | -0.79748904 |
| homeostatic | 9dpa | 85.93091341 | 46.36836717 | 66.14964029 | -0.886272824 |
| homeostatic | 9dpa | 30.75690255 | 7.629902142 | 19.19340235 | -2.014393985 |
| homeostatic | 9dpa | 58.38080625 | 12.32729706 | 35.35405166 | -2.246136572 |
| homeostatic | 9dpa | 159.8093937 | 190.039767 | 174.9245803 | 0.247528709 |
| homeostatic | 9dpa | 54.87886701 | 88.74889037 | 71.81387869 | 0.693715309 |
| homeostatic | 9dpa | 70.14578713 | 202.8652239 | 136.5055055 | 1.531269813 |
| homeostatic | 9dpa | 894.4531387 | 1030.132722 | 962.2929305 | 0.205504321 |
| homeostatic | 9dpa | 394.5842371 | 273.00834 | 333.7962885 | -0.529305358 |
| homeostatic | 9dpa | 983.3479545 | 830.7162402 | 907.0320974 | -0.242363132 |
| homeostatic | 9dpa | 11.12854821 | 61.19216948 | 36.16035884 | 2.46182388 |
| homeostatic | 9dpa | 691.1977324 | 1099.639379 | 895.418556 | 0.66946444 |
| homeostatic | 9dpa | 66.35294447 | 42.5843261 | 54.46863529 | -0.647764306 |
| homeostatic | 9dpa | 877.5765598 | 1049.001943 | 963.2892516 | 0.256138544 |
| homeostatic | 9dpa | 288.1253074 | 200.6535828 | 244.3894451 | -0.524209204 |
| homeostatic | 9dpa | 28.83299376 | 52.99299151 | 40.91299263 | 0.878919678 |
| homeostatic | 9dpa | 4.058985148 | 37.07487927 | 20.56693221 | 3.18286181 |
| homeostatic | 9dpa | 170.9699509 | 239.6611651 | 205.315558 | 0.48636132 |
| homeostatic | 9dpa | 326.5073206 | 425.7338921 | 376.1206063 | 0.382150144 |
| homeostatic | 9dpa | 657.9861395 | 743.1443352 | 700.5652374 | 0.175575376 |
| homeostatic | 9dpa | 7.794937386 | 72.25849694 | 40.02671716 | 3.212214897 |
| homeostatic | 9dpa | 175.8938305 | 130.9406752 | 153.4172528 | -0.425563625 |
| homeostatic | 9dpa | 329.3209963 | 280.7213609 | 305.0211786 | -0.226479455 |
| homeostatic | 9dpa | 1315.153007 | 1080.881355 | 1198.017181 | -0.284312617 |
| homeostatic | 9dpa | 1465.493477 | 1558.567211 | 1512.030344 | 0.088137381 |
| homeostatic | 9dpa | 108.3000101 | 159.4820145 | 133.8910123 | 0.556029911 |
| homeostatic | 9dpa | 93.53863233 | 73.81535514 | 83.67699373 | -0.354535497 |
| homeostatic | 9dpa | 38.86516289 | 25.06389222 | 31.96452756 | -0.645097529 |
| homeostatic | 9dpa | 101.7258684 | 68.71385308 | 85.21986073 | -0.572840917 |
| homeostatic | 9dpa | 726.1159356 | 535.0293033 | 630.5726195 | -0.442381493 |
| homeostatic | 9dpa | 38.58531454 | 10.29495348 | 24.44013401 | -1.915383974 |
| homeostatic | 9dpa | 69.6050294 | 50.34892175 | 59.97697557 | -0.474296016 |
| homeostatic | 9dpa | 25.26534914 | 40.59808705 | 32.9317181 | 0.689341963 |
| homeostatic | 9dpa | 36.61395894 | 23.7941209 | 30.20403992 | -0.615246394 |

| | | | | | |
|---|---|---|---|---|---|
| homeostatic | 9dpa | 246.727266 | 28.1728009 | 137.4500334 | -3.131012994 |
| homeostatic | 9dpa | 139.4420987 | 33.49702062 | 86.46955966 | -2.056337605 |
| homeostatic | 9dpa | 45.56881257 | 22.73320523 | 34.1510089 | -0.989693554 |
| homeostatic | 9dpa | 43.47408187 | 30.40618236 | 36.94013211 | -0.521903024 |
| homeostatic | 9dpa | 41.11272105 | 28.16872773 | 34.64072439 | -0.550143312 |
| homeostatic | 9dpa | 274.7320714 | 203.9065668 | 239.3193191 | -0.43161017 |
| homeostatic | 9dpa | 99.40314091 | 123.2063309 | 111.3047359 | 0.308962208 |
| homeostatic | 9dpa | 43.24489711 | 33.62671809 | 38.4358076 | -0.381588593 |
| homeostatic | 9dpa | 62.61019771 | 51.44310622 | 57.02665197 | -0.300262363 |
| homeostatic | 9dpa | 338.840393 | 269.850714 | 304.3455535 | -0.330474291 |
| homeostatic | 9dpa | 78.68757029 | 46.45761547 | 62.57259288 | -0.769380053 |
| homeostatic | 9dpa | 70.63533083 | 37.28939958 | 53.9623652 | -0.925290385 |
| homeostatic | 9dpa | 216.5751873 | 188.8636908 | 202.7194391 | -0.197338061 |
| homeostatic | 9dpa | 3594.694363 | 4125.768845 | 3860.231604 | 0.198562782 |
| homeostatic | 9dpa | 14.65744637 | 251.791354 | 133.2244002 | 4.100918002 |
| homeostatic | 9dpa | 10899.95953 | 12617.47541 | 11758.71747 | 0.211245065 |
| homeostatic | 9dpa | 13.58938202 | 80.05551723 | 46.82244963 | 2.560692904 |
| homeostatic | 9dpa | 115.203434 | 96.88258151 | 106.0430077 | -0.250372045 |
| homeostatic | 9dpa | 43.30650174 | 76.59130485 | 59.94890329 | 0.826733026 |
| homeostatic | 9dpa | 211.9309691 | 134.2304677 | 173.0807184 | -0.659464028 |
| homeostatic | 9dpa | 167.6402629 | 286.9704666 | 227.3053648 | 0.774179133 |
| homeostatic | 9dpa | 78.75108934 | 48.97081508 | 63.86095221 | -0.691554729 |
| homeostatic | 9dpa | 369.4486062 | 293.2200434 | 331.3343248 | -0.333476879 |
| homeostatic | 9dpa | 96.17434617 | 61.52879697 | 78.85157157 | -0.646012215 |
| homeostatic | 9dpa | 397.417326 | 329.5191923 | 363.4682591 | -0.270515542 |
| homeostatic | 9dpa | 52.00847112 | 40.32242397 | 46.16544755 | -0.3768754 |
| homeostatic | 9dpa | 89.96284789 | 67.33503842 | 78.64894316 | -0.427209396 |
| homeostatic | 9dpa | 4118.240064 | 3574.010639 | 3846.125351 | -0.204724918 |
| homeostatic | 9dpa | 1474.554072 | 1852.618651 | 1663.586361 | 0.32986114 |
| homeostatic | 9dpa | 49.12478671 | 17.02126411 | 33.07302541 | -1.541761267 |
| homeostatic | 9dpa | 30.95505322 | 21.35640417 | 26.1557287 | -0.530671044 |
| homeostatic | 9dpa | 275.88296 | 196.0138212 | 235.9483906 | -0.491822673 |
| homeostatic | 9dpa | 364.6266722 | 293.2773126 | 328.9519924 | -0.31442623 |
| homeostatic | 9dpa | 95.55177655 | 75.7189736 | 85.63537508 | -0.331943704 |
| homeostatic | 9dpa | 1067.9433 | 1215.608555 | 1141.775927 | 0.188074794 |
| homeostatic | 9dpa | 59.39817173 | 15.71335005 | 37.55576089 | -1.924636462 |
| homeostatic | 9dpa | 91.12488636 | 68.26854664 | 79.6967165 | -0.412447938 |
| homeostatic | 9dpa | 1016.673075 | 1198.298141 | 1107.485608 | 0.236376487 |
| homeostatic | 9dpa | 35.33164684 | 98.90912283 | 67.12038483 | 1.486353932 |
| homeostatic | 9dpa | 99.1108561 | 74.03856886 | 86.57471248 | -0.409297852 |
| homeostatic | 9dpa | 30.27041829 | 47.33541732 | 38.80291781 | 0.642694231 |
| homeostatic | 9dpa | 85.23463556 | 52.42407924 | 68.8293574 | -0.702987461 |
| homeostatic | 9dpa | 17.62518731 | 48.09597157 | 32.86057944 | 1.44862479 |
| homeostatic | 9dpa | 510.995302 | 308.6984689 | 409.8468855 | -0.726672088 |
| homeostatic | 9dpa | 880.7591588 | 946.1991217 | 913.4791403 | 0.10511552 |

| | | | | | |
|---|---|---|---|---|---|
| homeostatic | 9dpa | 182.6882261 | 126.5338897 | 154.6110579 | -0.531949292 |
| homeostatic | 9dpa | 38.24071258 | 24.12061312 | 31.18066285 | -0.659634418 |
| homeostatic | 9dpa | 13.5112248 | 78.96179687 | 46.23651083 | 2.546292528 |
| homeostatic | 9dpa | 23.63371844 | 87.52808045 | 55.58089945 | 1.885556768 |
| homeostatic | 9dpa | 155.8596489 | 127.919561 | 141.8896049 | -0.286105865 |
| homeostatic | 9dpa | 34.95702956 | 74.62849147 | 54.79276052 | 1.092276802 |
| homeostatic | 9dpa | 102.7643839 | 62.28436849 | 82.52437619 | -0.726905645 |
| homeostatic | 9dpa | 145.9127999 | 105.7194698 | 125.8161349 | -0.454902807 |
| homeostatic | 9dpa | 51.42491893 | 29.24897987 | 40.3369494 | -0.807887528 |
| homeostatic | 9dpa | 1644.28796 | 1913.810111 | 1779.049035 | 0.21906189 |
| homeostatic | 9dpa | 207.9568203 | 241.9254989 | 224.9411596 | 0.216462707 |
| homeostatic | 9dpa | 56.28145854 | 77.0223778 | 66.65191817 | 0.459418227 |
| homeostatic | 9dpa | 182.7520382 | 49.24585778 | 115.998948 | -1.894540262 |
| homeostatic | 9dpa | 1243.249964 | 1357.998977 | 1300.62447 | 0.126903626 |
| homeostatic | 9dpa | 108.2776505 | 174.1776479 | 141.2276492 | 0.685680649 |
| homeostatic | 9dpa | 212.3806153 | 165.1670485 | 188.7738319 | -0.358240971 |
| homeostatic | 9dpa | 170.5202078 | 240.6376613 | 205.5789345 | 0.49546293 |
| homeostatic | 9dpa | 129.3904605 | 200.063918 | 164.7271892 | 0.628689335 |
| homeostatic | 9dpa | 53.39561156 | 38.18051874 | 45.78806515 | -0.500156743 |
| homeostatic | 9dpa | 81.96566383 | 124.6939954 | 103.3298296 | 0.600761432 |
| homeostatic | 9dpa | 1157.765204 | 1454.331407 | 1306.048305 | 0.328488877 |
| homeostatic | 9dpa | 155.4558047 | 179.9350552 | 167.69543 | 0.203901593 |
| homeostatic | 9dpa | 7.919379021 | 26.29035515 | 17.10486709 | 1.733091103 |
| homeostatic | 9dpa | 13.61624329 | 91.99409786 | 52.80517057 | 2.755701309 |
| homeostatic | 9dpa | 210.6383545 | 158.0968519 | 184.3676032 | -0.412551699 |
| homeostatic | 9dpa | 314.1811015 | 340.0491393 | 327.1151204 | 0.117505751 |
| homeostatic | 9dpa | 8.055886154 | 30.53739002 | 19.29663809 | 1.927146037 |
| homeostatic | 9dpa | 46.19151767 | 64.25700705 | 55.22426236 | 0.473850895 |
| homeostatic | 9dpa | 173.7709255 | 97.0348552 | 135.4028904 | -0.83961161 |
| homeostatic | 9dpa | 351.2692387 | 223.9556773 | 287.612458 | -0.650750404 |
| homeostatic | 9dpa | 1156.055938 | 820.2439437 | 988.1499407 | -0.495273866 |
| homeostatic | 9dpa | 48.62064612 | 8.385652888 | 28.5031495 | -2.52684798 |
| homeostatic | 9dpa | 740.3762575 | 615.0098393 | 677.6930484 | -0.269284601 |
| homeostatic | 9dpa | 20.48762241 | 53.3552629 | 36.92144265 | 1.383184868 |
| homeostatic | 9dpa | 89.2576763 | 133.2722777 | 111.264977 | 0.576231976 |
| homeostatic | 9dpa | 390.6564352 | 339.6344732 | 365.1454542 | -0.201843227 |
| homeostatic | 9dpa | 108.3076301 | 160.5416852 | 134.4246576 | 0.566877631 |
| homeostatic | 9dpa | 169.2607138 | 128.1164097 | 148.6885617 | -0.397825257 |
| homeostatic | 9dpa | 191.7182521 | 248.200992 | 219.959622 | 0.37024257 |
| homeostatic | 9dpa | 41.72804118 | 21.04189047 | 31.38496583 | -0.994686043 |
| homeostatic | 9dpa | 7.511770038 | 72.12940938 | 39.82058971 | 3.265344454 |
| homeostatic | 9dpa | 42.01049087 | 20.60585344 | 31.30817216 | -1.024406438 |
| homeostatic | 9dpa | 44.96557194 | 15.29794661 | 30.13175928 | -1.564555287 |
| homeostatic | 9dpa | 211.7891229 | 342.5212586 | 277.1551908 | 0.692395497 |
| homeostatic | 9dpa | 30.26051641 | 58.54934242 | 44.40492941 | 0.959640906 |

| | | | | | |
|---|---|---|---|---|---|
| homeostatic | 9dpa | 55.33224223 | 97.96522769 | 76.64873496 | 0.820969608 |
| homeostatic | 9dpa | 50.4449029 | 70.82896323 | 60.63693306 | 0.489561866 |
| homeostatic | 9dpa | 309.6664917 | 236.4446287 | 273.0555602 | -0.387778298 |
| homeostatic | 9dpa | 108.008665 | 163.3548702 | 135.6817676 | 0.594591925 |
| homeostatic | 9dpa | 22.06111153 | 12.01201089 | 17.03656121 | -0.881661433 |
| homeostatic | 9dpa | 85.17373457 | 104.5399831 | 94.85685882 | 0.289887095 |
| homeostatic | 9dpa | 93.34831257 | 15.29348866 | 54.32090062 | -2.606531184 |
| homeostatic | 9dpa | 50.20878337 | 34.05110845 | 42.12994591 | -0.555759766 |
| homeostatic | 9dpa | 147.2902721 | 162.3482812 | 154.8192766 | 0.146355398 |
| homeostatic | 9dpa | 73.75333268 | 56.73800699 | 65.24566983 | -0.38376375 |
| homeostatic | 9dpa | 86.99972097 | 72.48904443 | 79.7443827 | -0.256456969 |
| homeostatic | 9dpa | 90.32806422 | 141.6590913 | 115.9935778 | 0.651943787 |
| homeostatic | 9dpa | 41.54983168 | 29.90297462 | 35.72640315 | -0.485260776 |
| homeostatic | 9dpa | 991.8441503 | 1078.463274 | 1035.153712 | 0.121134948 |
| homeostatic | 9dpa | 194.2253789 | 282.0565556 | 238.1409673 | 0.534876437 |
| homeostatic | 9dpa | 72.60745435 | 39.23900113 | 55.92322774 | -0.886282628 |
| homeostatic | 9dpa | 1165.564563 | 1030.917508 | 1098.241036 | -0.178793931 |
| homeostatic | 9dpa | 103.8752849 | 65.19863152 | 84.5369582 | -0.672573937 |
| homeostatic | 9dpa | 51.83105563 | 33.906277 | 42.86866631 | -0.609144745 |
| homeostatic | 9dpa | 167.407642 | 255.481099 | 211.4443705 | 0.611495054 |
| homeostatic | 9dpa | 3975.558994 | 4468.747382 | 4222.153188 | 0.16856646 |
| homeostatic | 9dpa | 618.0509494 | 685.7206036 | 651.8857765 | 0.152244501 |
| homeostatic | 9dpa | 1735.483726 | 1868.739806 | 1802.111766 | 0.108261339 |
| homeostatic | 9dpa | 1119.153401 | 923.7878347 | 1021.470618 | -0.277767563 |
| homeostatic | 9dpa | 124.3165159 | 96.39167495 | 110.3540954 | -0.358787065 |
| homeostatic | 9dpa | 39.71381148 | 9.970888608 | 24.84235004 | -2.005319325 |
| homeostatic | 9dpa | 510.9545345 | 580.6036251 | 545.7790798 | 0.186804886 |
| homeostatic | 9dpa | 2255.805596 | 2818.567194 | 2537.186395 | 0.321149652 |
| homeostatic | 9dpa | 32.2146856 | 45.0600556 | 38.6373706 | 0.484263196 |
| homeostatic | 9dpa | 894.2911568 | 1005.407381 | 949.8492689 | 0.167138549 |
| homeostatic | 9dpa | 653.780631 | 363.3577218 | 508.5691764 | -0.84759079 |
| homeostatic | 9dpa | 58.76294964 | 40.908986 | 49.83596782 | -0.519218336 |
| homeostatic | 9dpa | 237.4128229 | 180.1769312 | 208.7948771 | -0.396270336 |
| homeostatic | 9dpa | 150.2670093 | 89.80702913 | 120.0370192 | -0.738042313 |
| homeostatic | 9dpa | 126.3887795 | 150.5324263 | 138.4606029 | 0.25317324 |
| homeostatic | 9dpa | 43.48179099 | 12.16551607 | 27.82365353 | -1.830015354 |
| homeostatic | 9dpa | 119.8188083 | 20.3167646 | 70.06778644 | -2.559759677 |
| homeostatic | 9dpa | 246.0585384 | 201.5119975 | 223.7852679 | -0.291433099 |
| homeostatic | 9dpa | 83.75346271 | 55.40994179 | 69.58170225 | -0.596573011 |
| homeostatic | 9dpa | 677.689169 | 794.527223 | 736.108196 | 0.230164706 |
| homeostatic | 9dpa | 1405.054363 | 1145.400896 | 1275.227629 | -0.294676302 |
| homeostatic | 9dpa | 126.9340276 | 141.8389033 | 134.3864654 | 0.161607151 |
| homeostatic | 9dpa | 21.78242419 | 53.6590491 | 37.72073665 | 1.30218314 |
| homeostatic | 9dpa | 1429.865066 | 1611.149821 | 1520.507443 | 0.173499452 |
| homeostatic | 9dpa | 121.834968 | 151.1767738 | 136.5058709 | 0.315291129 |

| | | | | | |
|---|---|---|---|---|---|
| homeostatic | 9dpa | 131.1137593 | 116.8282762 | 123.9710178 | -0.175663307 |
| homeostatic | 9dpa | 100.6068444 | 118.2359445 | 109.4213945 | 0.23422474 |
| homeostatic | 9dpa | 58.38908265 | 77.7802027 | 68.08464268 | 0.423603133 |
| homeostatic | 9dpa | 49.04648903 | 64.84166851 | 56.94407877 | 0.389513126 |
| homeostatic | 9dpa | 79.71371886 | 96.55821651 | 88.13596768 | 0.266259845 |
| homeostatic | 9dpa | 364.4926826 | 280.5546942 | 322.5236884 | -0.378150645 |
| homeostatic | 9dpa | 173.4547048 | 59.16371465 | 116.3092097 | -1.554077493 |
| homeostatic | 9dpa | 159.3284639 | 112.114137 | 135.7213004 | -0.504236343 |
| homeostatic | 9dpa | 31.00997953 | 14.91888619 | 22.96443286 | -1.045906521 |
| homeostatic | 9dpa | 1289.007187 | 1414.063142 | 1351.535165 | 0.133432538 |
| homeostatic | 9dpa | 81.84727371 | 66.10058911 | 73.97393141 | -0.319300274 |
| homeostatic | 9dpa | 24.38038913 | 37.41348893 | 30.89693903 | 0.61851427 |
| homeostatic | 9dpa | 197.8729182 | 257.9323492 | 227.9026337 | 0.379849552 |
| homeostatic | 9dpa | 18171.13776 | 15548.8088 | 16859.97328 | -0.224760481 |
| homeostatic | 9dpa | 80.35296736 | 140.8086251 | 110.5807962 | 0.808899736 |
| homeostatic | 9dpa | 20.50792929 | 41.15278315 | 30.83035622 | 0.999247417 |
| homeostatic | 9dpa | 8.320029809 | 76.66139096 | 42.49071038 | 3.205473148 |
| homeostatic | 9dpa | 52.10845254 | 17.32439307 | 34.71642281 | -1.590692996 |
| homeostatic | 9dpa | 79.70440198 | 45.37746499 | 62.54093349 | -0.811343128 |
| homeostatic | 9dpa | 30.10478512 | 14.55639722 | 22.33059117 | -1.053458355 |
| homeostatic | 9dpa | 362.8823116 | 280.1824471 | 321.5323794 | -0.370275445 |
| homeostatic | 9dpa | 20.20568679 | 33.49923157 | 26.85245918 | 0.727220217 |
| homeostatic | 9dpa | 311.1231624 | 385.2959103 | 348.2095364 | 0.30806209 |
| homeostatic | 9dpa | 165.341062 | 50.6007394 | 107.9709007 | -1.71122355 |
| homeostatic | 9dpa | 50.98897504 | 69.4461622 | 60.21756862 | 0.447700919 |
| homeostatic | 9dpa | 57.67800144 | 141.3090112 | 99.49350632 | 1.2918023 |
| homeostatic | 9dpa | 99.1389461 | 59.08839359 | 79.11366984 | -0.754330817 |
| homeostatic | 9dpa | 1690.472265 | 1503.108559 | 1596.790412 | -0.169223118 |
| homeostatic | 9dpa | 148.6514388 | 102.9478779 | 125.7996584 | -0.525956964 |
| homeostatic | 9dpa | 153.3778013 | 273.5850502 | 213.4814257 | 0.833559161 |
| homeostatic | 9dpa | 13.07142247 | 41.89989435 | 27.48565841 | 1.683314 |
| homeostatic | 9dpa | 127.7774581 | 151.1103002 | 139.4438791 | 0.242768736 |
| homeostatic | 9dpa | 376.6206552 | 345.9021263 | 361.2613908 | -0.123129944 |
| homeostatic | 9dpa | 282.3451 | 258.1460826 | 270.2455913 | -0.130980184 |
| homeostatic | 9dpa | 114.9611207 | 58.98872856 | 86.97492463 | -0.962642117 |
| homeostatic | 9dpa | 299.0615893 | 258.2440918 | 278.6528405 | -0.210695563 |
| homeostatic | 9dpa | 123.8543988 | 110.0691023 | 116.9617506 | -0.179362816 |
| homeostatic | 9dpa | 100.4964502 | 140.6183976 | 120.5574239 | 0.484108226 |
| homeostatic | 9dpa | 2675.245073 | 2476.784369 | 2576.014721 | -0.112119614 |
| homeostatic | 9dpa | 1223.069296 | 1330.550311 | 1276.809804 | 0.123137828 |
| homeostatic | 9dpa | 48.90406963 | 19.13547769 | 34.01977366 | -1.347674296 |
| homeostatic | 9dpa | 411.9739096 | 439.5362794 | 425.7550945 | 0.101084325 |
| homeostatic | 9dpa | 90.72625737 | 54.43878847 | 72.58252292 | -0.730697422 |
| homeostatic | 9dpa | 91.84227742 | 248.1130103 | 169.9776439 | 1.433596659 |
| homeostatic | 9dpa | 207.6908239 | 114.1383472 | 160.9145856 | -0.863486576 |

| | | | | | |
|---|---|---|---|---|---|
| homeostatic | 9dpa | 33.10686207 | 18.05009073 | 25.5784764 | -0.867177227 |
| homeostatic | 9dpa | 15.88151729 | 58.13660809 | 37.00906269 | 1.874611519 |
| homeostatic | 9dpa | 5.637479372 | 96.3023184 | 50.96989889 | 4.090369492 |
| homeostatic | 9dpa | 71.40284372 | 50.89528148 | 61.1490626 | -0.494615063 |
| homeostatic | 9dpa | 45.98189757 | 4.822371325 | 25.40213445 | -3.255770855 |
| homeostatic | 9dpa | 13.85502904 | 50.32349875 | 32.0892639 | 1.858950676 |
| homeostatic | 9dpa | 71.7843815 | 18.33190358 | 45.05814254 | -1.962875926 |
| homeostatic | 9dpa | 126.7132748 | 148.4828774 | 137.5980761 | 0.235004455 |
| homeostatic | 9dpa | 51.03819396 | 27.1959775 | 39.11708573 | -0.902185165 |
| homeostatic | 9dpa | 31.70904588 | 23.69231071 | 27.7006783 | -0.411264329 |
| homeostatic | 9dpa | 486.6701839 | 724.347043 | 605.5086135 | 0.574714648 |
| homeostatic | 9dpa | 314.620234 | 365.8747577 | 340.2474958 | 0.217549246 |
| homeostatic | 9dpa | 617.5752628 | 569.9153858 | 593.7453243 | -0.120147572 |
| homeostatic | 9dpa | 55094.89949 | 64695.56918 | 59895.23433 | 0.231746009 |
| homeostatic | 9dpa | 1559.393836 | 1248.472493 | 1403.933164 | -0.320900594 |
| homeostatic | 9dpa | 187.8727029 | 110.9846048 | 149.4286538 | -0.759598423 |
| homeostatic | 9dpa | 930.1840327 | 1063.782845 | 996.9834389 | 0.192513239 |
| homeostatic | 9dpa | 25.02620998 | 37.72178767 | 31.37399883 | 0.59552749 |
| homeostatic | 9dpa | 150.4450511 | 188.3401757 | 169.3926134 | 0.320868891 |
| homeostatic | 9dpa | 35.64535339 | 89.00978391 | 62.32756865 | 1.320833991 |
| homeostatic | 9dpa | 91.62544309 | 76.19765775 | 83.91155042 | -0.278856745 |
| homeostatic | 9dpa | 49.62867621 | 71.94309396 | 60.78588509 | 0.52953727 |
| homeostatic | 9dpa | 289.3157957 | 201.1867989 | 245.2512973 | -0.526538755 |
| homeostatic | 9dpa | 219.2590008 | 151.0057739 | 185.1323874 | -0.540638326 |
| homeostatic | 9dpa | 173.0044931 | 148.9117353 | 160.9581142 | -0.215514536 |
| homeostatic | 9dpa | 513.8101867 | 700.5144748 | 607.1623308 | 0.447682302 |
| homeostatic | 9dpa | 558.8723533 | 521.3499682 | 540.1111608 | -0.101823534 |
| homeostatic | 9dpa | 37.15088249 | 21.2172346 | 29.18405855 | -0.820442244 |
| homeostatic | 9dpa | 306.9457425 | 280.5171283 | 293.7314354 | -0.130180378 |
| homeostatic | 9dpa | 129.9810513 | 63.14796412 | 96.56450771 | -1.041771898 |
| homeostatic | 9dpa | 939.77115 | 1131.893183 | 1035.832166 | 0.268460767 |
| homeostatic | 9dpa | 26.18415864 | 10.58667424 | 18.38541644 | -1.297539519 |
| homeostatic | 9dpa | 620.3356533 | 782.8657894 | 701.6007214 | 0.336772103 |
| homeostatic | 9dpa | 137.9406453 | 109.8049242 | 123.8727848 | -0.337577719 |
| homeostatic | 9dpa | 259.7466285 | 297.3969409 | 278.5717847 | 0.195975852 |
| homeostatic | 9dpa | 170.8998218 | 113.0428967 | 141.9713592 | -0.589528062 |
| homeostatic | 9dpa | 78.49922371 | 132.8280308 | 105.6636273 | 0.75431523 |
| homeostatic | 9dpa | 43.33454222 | 61.98070945 | 52.65762584 | 0.526269346 |
| homeostatic | 9dpa | 80.6466538 | 53.76437513 | 67.20551447 | -0.584809084 |
| homeostatic | 9dpa | 44.76561694 | 118.2078919 | 81.48675443 | 1.399058228 |
| homeostatic | 9dpa | 32.07712618 | 140.4272092 | 86.25216769 | 2.130400065 |
| homeostatic | 9dpa | 436.0105955 | 396.178752 | 416.0946737 | -0.136192417 |
| homeostatic | 9dpa | 83.38709525 | 58.3064465 | 70.84677088 | -0.519933976 |
| homeostatic | 9dpa | 72.39722917 | 44.42013889 | 58.40868403 | -0.71574354 |
| homeostatic | 9dpa | 66.90756804 | 116.9270481 | 91.91730809 | 0.807263674 |

| | | | | | |
|---|---|---|---|---|---|
| homeostatic | 9dpa | 58.68705591 | 27.35895126 | 43.02300359 | -1.105027563 |
| homeostatic | 9dpa | 80.26933188 | 21.68599707 | 50.97766447 | -1.881109284 |
| homeostatic | 9dpa | 18.44424735 | 31.23244302 | 24.83834518 | 0.765378216 |
| homeostatic | 9dpa | 990.4380231 | 826.5786711 | 908.5083471 | -0.259804319 |
| homeostatic | 9dpa | 23.79588073 | 14.20679098 | 19.00133585 | -0.748526838 |
| homeostatic | 9dpa | 192.2190887 | 45.64811864 | 118.9336037 | -2.075456894 |
| homeostatic | 9dpa | 283.0432032 | 355.9363697 | 319.4897865 | 0.329751085 |
| homeostatic | 9dpa | 22.7350922 | 61.93577491 | 42.33543355 | 1.441172119 |
| homeostatic | 9dpa | 20.47065207 | 81.56079717 | 51.01572462 | 1.993337375 |
| homeostatic | 9dpa | 142.5568298 | 185.1453741 | 163.851102 | 0.376211846 |
| homeostatic | 9dpa | 52.16041662 | 33.13814216 | 42.64927939 | -0.657503155 |
| homeostatic | 9dpa | 84.20160339 | 35.00249672 | 59.60205005 | -1.265443781 |
| homeostatic | 9dpa | 4504.111026 | 4819.425485 | 4661.768255 | 0.098426583 |
| homeostatic | 9dpa | 41.97275339 | 54.29065688 | 48.13170513 | 0.36769036 |
| homeostatic | 9dpa | 152.6275499 | 59.23408194 | 105.9308159 | -1.362901183 |
| homeostatic | 9dpa | 26.7915022 | 15.76707376 | 21.27928798 | -0.758443058 |
| homeostatic | 9dpa | 48.45972546 | 19.24146506 | 33.85059526 | -1.327035752 |
| homeostatic | 9dpa | 108.0875149 | 129.2413556 | 118.6644353 | 0.261037275 |
| homeostatic | 9dpa | 122.6794598 | 147.0546529 | 134.8670564 | 0.271867444 |
| homeostatic | 9dpa | 35.24047798 | 47.9884213 | 41.61444964 | 0.45475357 |
| homeostatic | 9dpa | 173.749384 | 243.2883119 | 208.518848 | 0.482563975 |
| homeostatic | 9dpa | 66.12367128 | 77.95955991 | 72.0416156 | 0.245716228 |
| homeostatic | 9dpa | 75.13295881 | 185.4020485 | 130.2675036 | 1.301906962 |
| homeostatic | 9dpa | 116.1660068 | 78.05781479 | 97.11191079 | -0.569354191 |
| homeostatic | 9dpa | 29.0408233 | 44.04418921 | 36.54250625 | 0.599053464 |
| homeostatic | 9dpa | 212.933817 | 155.6475331 | 184.290675 | -0.453091976 |
| homeostatic | 9dpa | 190.9771249 | 166.0449665 | 178.5110457 | -0.196583301 |
| homeostatic | 9dpa | 47.70740949 | 26.37672964 | 37.04206956 | -0.860502426 |
| homeostatic | 9dpa | 38.55790739 | 6.799097385 | 22.67850239 | -2.495333484 |
| homeostatic | 9dpa | 98.50197213 | 26.87638899 | 62.68918056 | -1.870227083 |
| homeostatic | 9dpa | 1505.9937 | 1625.587802 | 1565.790751 | 0.108580011 |
| homeostatic | 9dpa | 1901.781039 | 2079.161532 | 1990.471285 | 0.129743377 |
| homeostatic | 9dpa | 166.8591929 | 182.9048487 | 174.8820208 | 0.132123129 |
| homeostatic | 9dpa | 40.81305474 | 10.73288968 | 25.77297221 | -1.91624875 |
| homeostatic | 9dpa | 252.9855564 | 306.3894802 | 279.6875183 | 0.277558115 |
| homeostatic | 9dpa | 425.5514384 | 509.6263061 | 467.5888723 | 0.259094798 |
| homeostatic | 9dpa | 140.7472301 | 33.07859032 | 86.9129102 | -2.085333914 |
| homeostatic | 9dpa | 223.9415601 | 186.2370726 | 205.0893163 | -0.273253054 |
| homeostatic | 9dpa | 27.7236976 | 48.77374532 | 38.24872146 | 0.806734617 |
| homeostatic | 9dpa | 75.67961892 | 62.81380918 | 69.24671405 | -0.268810851 |
| homeostatic | 9dpa | 80.97394325 | 111.5428927 | 96.25841795 | 0.466600839 |
| homeostatic | 9dpa | 56.92302127 | 17.63973539 | 37.28137833 | -1.691049105 |
| homeostatic | 9dpa | 6294.22512 | 6914.488092 | 6604.356606 | 0.135615559 |
| homeostatic | 9dpa | 632.2689737 | 66.14760569 | 349.2082897 | -3.25670556 |
| homeostatic | 9dpa | 2043.592962 | 1797.081642 | 1920.337302 | -0.185670849 |

| | | | | | |
|---|---|---|---|---|---|
| homeostatic | 9dpa | 103.9466611 | 75.83794626 | 89.89230368 | -0.455767752 |
| homeostatic | 9dpa | 64.31950562 | 95.63760049 | 79.97855305 | 0.571517946 |
| homeostatic | 9dpa | 585.7760933 | 695.7436232 | 640.7598583 | 0.247888664 |
| homeostatic | 9dpa | 43.73948487 | 86.44565368 | 65.09256928 | 0.980546661 |
| homeostatic | 9dpa | 178.3061733 | 145.8592411 | 162.0827072 | -0.295566324 |
| homeostatic | 9dpa | 358.0128421 | 515.5906255 | 436.8017338 | 0.526386506 |
| homeostatic | 9dpa | 351.397829 | 253.490584 | 302.4442065 | -0.471154241 |
| homeostatic | 9dpa | 105.7440781 | 151.4295132 | 128.5867956 | 0.517505632 |
| homeostatic | 9dpa | 54.99858084 | 44.3039563 | 49.65126857 | -0.304879789 |
| homeostatic | 9dpa | 936.3569531 | 993.6382193 | 964.9975862 | 0.086437696 |
| homeostatic | 9dpa | 224.5446701 | 201.5681483 | 213.0564092 | -0.146692448 |
| homeostatic | 9dpa | 105.0446066 | 90.81137689 | 97.92799175 | -0.205334596 |
| homeostatic | 9dpa | 71.33690807 | 46.1283364 | 58.73262223 | -0.63064805 |
| homeostatic | 9dpa | 151.5533863 | 123.2157491 | 137.3845677 | -0.289029396 |
| homeostatic | 9dpa | 9282.536672 | 9977.288506 | 9629.912589 | 0.104363668 |
| homeostatic | 9dpa | 70.4064393 | 82.08239298 | 76.24441614 | 0.231681526 |
| homeostatic | 9dpa | 14.95549332 | 25.25422971 | 20.10486152 | 0.759888008 |
| homeostatic | 9dpa | 57.99134857 | 9.929210192 | 33.96027938 | -2.539581343 |
| homeostatic | 9dpa | 424.5889858 | 337.5843558 | 381.0866708 | -0.331137709 |
| homeostatic | 9dpa | 201.9128998 | 152.2746572 | 177.0937785 | -0.412643967 |
| homeostatic | 9dpa | 90.19881753 | 66.49168759 | 78.34525256 | -0.443873803 |
| homeostatic | 9dpa | 66.38625293 | 45.16677174 | 55.77651233 | -0.550578168 |
| homeostatic | 9dpa | 767.9755881 | 1007.969134 | 887.972361 | 0.391614899 |
| homeostatic | 9dpa | 17.15776813 | 43.25458475 | 30.20617644 | 1.336298077 |
| homeostatic | 9dpa | 1524.169159 | 1740.617077 | 1632.393118 | 0.1913817 |
| homeostatic | 9dpa | 268.708307 | 151.0419492 | 209.8751281 | -0.829695502 |
| homeostatic | 9dpa | 11.69240608 | 64.66609597 | 38.17925103 | 2.467231496 |
| homeostatic | 9dpa | 153.7636844 | 173.5554927 | 163.6595886 | 0.173120155 |
| homeostatic | 9dpa | 3147.298929 | 3467.926992 | 3307.61296 | 0.139651961 |
| homeostatic | 9dpa | 582.387765 | 627.3898246 | 604.8887948 | 0.110170673 |
| homeostatic | 9dpa | 85.37961562 | 60.83090139 | 73.1052585 | -0.477293726 |
| homeostatic | 9dpa | 97.16821466 | 34.39778717 | 65.78300092 | -1.498280248 |
| homeostatic | 9dpa | 67.60109854 | 96.15158594 | 81.87634224 | 0.50951734 |
| homeostatic | 9dpa | 98.00562544 | 120.4453164 | 109.2254709 | 0.301099228 |
| homeostatic | 9dpa | 37.52191631 | 147.9808058 | 92.75136107 | 1.980729341 |
| homeostatic | 9dpa | 481.17402 | 310.0220426 | 395.5980313 | -0.632257282 |
| homeostatic | 9dpa | 91.6139493 | 258.7725624 | 175.1932559 | 1.497621461 |
| homeostatic | 9dpa | 35268.82266 | 53543.84131 | 44406.33199 | 0.602330039 |
| homeostatic | 9dpa | 78.16125121 | 96.0104213 | 87.08583626 | 0.302540227 |
| homeostatic | 9dpa | 4.960981847 | 44.3022656 | 24.63162372 | 3.15199786 |
| homeostatic | 9dpa | 2774.207303 | 2291.50771 | 2532.857507 | -0.275349436 |
| homeostatic | 9dpa | 41.3407386 | 75.28694059 | 58.3138396 | 0.864081697 |
| homeostatic | 9dpa | 210.000006 | 268.4929098 | 239.2464579 | 0.35778272 |
| homeostatic | 9dpa | 28.1595211 | 35.45697254 | 31.80824682 | 0.329781097 |
| homeostatic | 9dpa | 45.63756666 | 26.62888985 | 36.13322826 | -0.787777159 |

| | | | | | |
|---|---|---|---|---|---|
| homeostatic | 9dpa | 164.4202032 | 131.3145046 | 147.8673539 | -0.3243752 |
| homeostatic | 9dpa | 164.4202032 | 131.3145046 | 147.8673539 | -0.3243752 |
| homeostatic | 9dpa | 164.4202032 | 131.3145046 | 147.8673539 | -0.3243752 |
| homeostatic | 9dpa | 164.4202032 | 131.3145046 | 147.8673539 | -0.3243752 |
| homeostatic | 9dpa | 79.37736488 | 103.9760794 | 91.67672214 | 0.388278681 |
| homeostatic | 9dpa | 104.4663775 | 67.34414149 | 85.90525948 | -0.629756187 |
| homeostatic | 9dpa | 38.39118515 | 21.11463904 | 29.75291209 | -0.868536387 |
| homeostatic | 9dpa | 53.2799514 | 119.4669526 | 86.373452 | 1.16359392 |
| homeostatic | 9dpa | 60.55595425 | 22.87332114 | 41.7146377 | -1.407941748 |
| homeostatic | 9dpa | 185.9770088 | 215.4576713 | 200.7173401 | 0.206473141 |
| homeostatic | 9dpa | 4295.854144 | 3701.308254 | 3998.581199 | -0.215340417 |
| homeostatic | 9dpa | 44.11733635 | 72.76075839 | 58.43904737 | 0.716028573 |
| homeostatic | 9dpa | 64.21991465 | 45.34894062 | 54.78442764 | -0.507375276 |
| homeostatic | 9dpa | 223.6386057 | 306.6290515 | 265.1338286 | 0.454956189 |
| homeostatic | 9dpa | 583.1320145 | 479.2709098 | 531.2014621 | -0.28162505 |
| homeostatic | 9dpa | 31.21866832 | 5.433553325 | 18.32611082 | -2.520940898 |
| homeostatic | 9dpa | 153.0979695 | 206.5965852 | 179.8472773 | 0.433351226 |
| homeostatic | 9dpa | 228.1292073 | 190.7553008 | 209.442254 | -0.252976251 |
| homeostatic | 9dpa | 148.7594924 | 24.56727359 | 86.66338297 | -2.596240273 |
| homeostatic | 9dpa | 74.94690885 | 94.06771346 | 84.50731115 | 0.328363092 |
| homeostatic | 9dpa | 107.3994412 | 125.270183 | 116.3348121 | 0.229016759 |
| homeostatic | 9dpa | 81.58116883 | 54.59981282 | 68.09049083 | -0.580326085 |
| homeostatic | 9dpa | 44.99771608 | 80.00107234 | 62.49939421 | 0.828111393 |
| homeostatic | 9dpa | 33.79285478 | 85.59414806 | 59.69350142 | 1.340555032 |
| homeostatic | 9dpa | 661.3726998 | 471.0623771 | 566.2175384 | -0.489222263 |
| homeostatic | 9dpa | 106.3068141 | 142.9237206 | 124.6152673 | 0.424194487 |
| homeostatic | 9dpa | 1678.660368 | 1596.862884 | 1637.761626 | -0.073783951 |
| homeostatic | 9dpa | 107.1823482 | 122.8867442 | 115.0345462 | 0.203521021 |
| homeostatic | 9dpa | 1852.006418 | 2021.758661 | 1936.88254 | 0.127673884 |
| homeostatic | 9dpa | 105.3645726 | 121.6413399 | 113.5029563 | 0.201479222 |
| homeostatic | 9dpa | 48.00123665 | 62.191608 | 55.09642232 | 0.364474808 |
| homeostatic | 9dpa | 265.7100663 | 232.8277919 | 249.2689291 | -0.186662017 |
| homeostatic | 9dpa | 89.95922865 | 115.7826273 | 102.870928 | 0.3565871 |
| homeostatic | 9dpa | 908.6153045 | 681.008996 | 794.8121502 | -0.416632179 |
| homeostatic | 9dpa | 717.936776 | 772.5530413 | 745.2449086 | 0.108941886 |
| homeostatic | 9dpa | 62.08243671 | 166.5751958 | 114.3288162 | 1.423595788 |
| homeostatic | 9dpa | 398.4603437 | 253.8707826 | 326.1655631 | -0.652066554 |
| homeostatic | 9dpa | 89.17625655 | 70.45063527 | 79.81344591 | -0.351385983 |
| homeostatic | 9dpa | 1361.945667 | 1439.626053 | 1400.78586 | 0.080791688 |
| homeostatic | 9dpa | 42.13531489 | 33.23742569 | 37.68637029 | -0.347224813 |
| homeostatic | 9dpa | 130.6532047 | 151.9298857 | 141.2915452 | 0.217268934 |
| homeostatic | 9dpa | 71.30820769 | 7.94555341 | 39.62688055 | -3.173718514 |
| homeostatic | 9dpa | 4.557155831 | 26.02134778 | 15.28925181 | 2.516754809 |
| homeostatic | 9dpa | 119.8723816 | 59.95239354 | 89.91238756 | -1.001288602 |
| homeostatic | 9dpa | 192.5964003 | 130.8488857 | 161.722643 | -0.555203058 |

| | | | | | |
|---|---|---|---|---|---|
| homeostatic | 9dpa | 651.8209842 | 455.0823674 | 553.4516758 | -0.517444394 |
| homeostatic | 9dpa | 70.73541009 | 26.26672848 | 48.50106928 | -1.433778949 |
| homeostatic | 9dpa | 8.503777567 | 24.06880258 | 16.28629007 | 1.507417924 |
| homeostatic | 9dpa | 48.93523324 | 33.96109433 | 41.44816379 | -0.540009212 |
| homeostatic | 9dpa | 331.6204227 | 119.6214759 | 225.6209493 | -1.472224083 |
| homeostatic | 9dpa | 453.3006735 | 517.631715 | 485.4661942 | 0.190619433 |
| homeostatic | 9dpa | 132.5892788 | 154.1493178 | 143.3692983 | 0.225362577 |
| homeostatic | 9dpa | 57.98803465 | 42.84361084 | 50.41582275 | -0.422738429 |
| homeostatic | 9dpa | 9.706701443 | 84.00134317 | 46.85402231 | 3.115442812 |
| homeostatic | 9dpa | 928.7481617 | 841.2346142 | 884.991388 | -0.139562094 |
| homeostatic | 9dpa | 385.8327387 | 469.9693795 | 427.9010591 | 0.286874453 |
| homeostatic | 9dpa | 132.1249208 | 164.0433128 | 148.0841168 | 0.31670969 |
| homeostatic | 9dpa | 58.82032982 | 78.44375303 | 68.63204143 | 0.409189537 |
| homeostatic | 9dpa | 32.3071039 | 41.34896539 | 36.82803465 | 0.375524438 |
| homeostatic | 9dpa | 46.19300767 | 36.91949217 | 41.55624992 | -0.320864842 |
| homeostatic | 9dpa | 288.5234155 | 77.13029494 | 182.8268552 | -1.904897212 |
| homeostatic | 9dpa | 206.3060378 | 180.6573533 | 193.4816955 | -0.188709795 |
| homeostatic | 9dpa | 118.5636664 | 98.74455015 | 108.6541083 | -0.257726645 |
| homeostatic | 9dpa | 91.87351633 | 104.7876027 | 98.33055953 | 0.1847356 |
| homeostatic | 9dpa | 243.5453242 | 297.4023799 | 270.4738521 | 0.286619494 |
| homeostatic | 9dpa | 34.8476265 | 14.24539983 | 24.54651316 | -1.294212293 |
| homeostatic | 9dpa | 525.1266164 | 448.1752795 | 486.650948 | -0.231780498 |
| homeostatic | 9dpa | 1449.763301 | 1544.069972 | 1496.916636 | 0.090727983 |
| homeostatic | 9dpa | 130.4614825 | 87.51900368 | 108.9902431 | -0.576734517 |
| homeostatic | 9dpa | 752.0814814 | 855.3073312 | 803.6944063 | 0.183654622 |
| homeostatic | 9dpa | 86.33022414 | 53.31390051 | 69.82206233 | -0.690231802 |
| homeostatic | 9dpa | 109.9282708 | 129.0714966 | 119.4998837 | 0.22676199 |
| homeostatic | 9dpa | 51.49935593 | 72.53664414 | 62.01800003 | 0.494177456 |
| homeostatic | 9dpa | 8408.045096 | 7754.715702 | 8081.380399 | -0.116945568 |
| homeostatic | 9dpa | 125.0257415 | 75.00503594 | 100.0153887 | -0.742791435 |
| homeostatic | 9dpa | 59.96108089 | 22.99085659 | 41.47596874 | -1.385469468 |
| homeostatic | 9dpa | 14.13870523 | 50.92837995 | 32.53354259 | 1.850388174 |
| homeostatic | 9dpa | 119.7748312 | 159.5502075 | 139.6625194 | 0.414760886 |
| homeostatic | 9dpa | 63.54031502 | 48.34312911 | 55.94172206 | -0.382782354 |
| homeostatic | 9dpa | 12.36732283 | 67.94702384 | 40.15717333 | 2.457784437 |
| homeostatic | 9dpa | 45.36083661 | 31.95505087 | 38.65794374 | -0.510956391 |
| homeostatic | 9dpa | 17051.21814 | 23351.48804 | 20201.35309 | 0.453662709 |
| homeostatic | 9dpa | 174.0018463 | 200.9439912 | 187.4729188 | 0.20237089 |
| homeostatic | 9dpa | 52.77563197 | 210.8219771 | 131.7988045 | 1.99758591 |
| homeostatic | 9dpa | 37.68208104 | 15.83318598 | 26.75763351 | -1.249745189 |
| homeostatic | 9dpa | 76.24685979 | 36.41728379 | 56.33207179 | -1.069211629 |
| homeostatic | 9dpa | 525.4387715 | 640.5655078 | 583.0021396 | 0.285623224 |
| homeostatic | 9dpa | 54.30397596 | 31.63700321 | 42.97048959 | -0.777560966 |
| homeostatic | 9dpa | 1702.22083 | 1574.612638 | 1638.416734 | -0.111871103 |
| homeostatic | 9dpa | 208.7782176 | 94.02711154 | 151.4026646 | -1.148750748 |

| | | | | | |
|---|---|---|---|---|---|
| homeostatic | 9dpa | 30.08977747 | 21.4328068 | 25.76129213 | -0.486956488 |
| homeostatic | 9dpa | 240.4863147 | 192.6622187 | 216.5742667 | -0.325610259 |
| homeostatic | 9dpa | 118.9005196 | 191.8771572 | 155.3888384 | 0.69117066 |
| homeostatic | 9dpa | 7.532629319 | 45.00989768 | 26.2712635 | 2.579783425 |
| homeostatic | 9dpa | 321.8048474 | 351.9325814 | 336.8687144 | 0.136736337 |
| homeostatic | 9dpa | 105.8253253 | 91.63269073 | 98.72900801 | -0.220667613 |
| homeostatic | 9dpa | 97.46020759 | 55.63811596 | 76.54916178 | -0.815966734 |
| homeostatic | 9dpa | 169.0655155 | 141.2775362 | 155.1715258 | -0.259491443 |
| homeostatic | 9dpa | 5.186481022 | 44.68502526 | 24.93575314 | 3.100202549 |
| homeostatic | 9dpa | 37.29706231 | 29.88017561 | 33.58861896 | -0.339145721 |
| homeostatic | 9dpa | 22.49435753 | 38.05476545 | 30.27456149 | 0.759854791 |
| homeostatic | 9dpa | 77.67507751 | 8.68226276 | 43.17867013 | -3.152804721 |
| homeostatic | 9dpa | 47.85682041 | 22.91532999 | 35.3860752 | -1.065336591 |
| homeostatic | 9dpa | 30.66008705 | 181.1663456 | 105.9132163 | 2.562596512 |
| homeostatic | 9dpa | 128.0417952 | 111.0895947 | 119.565695 | -0.214744005 |
| homeostatic | 9dpa | 754.3387151 | 2781.204939 | 1767.771827 | 1.882440263 |
| homeostatic | 9dpa | 520.8930901 | 431.3589481 | 476.1260191 | -0.270030406 |
| homeostatic | 9dpa | 109.3145315 | 88.01976089 | 98.66714618 | -0.30829788 |
| homeostatic | 9dpa | 78.19210733 | 56.3153431 | 67.25372522 | -0.482327342 |
| homeostatic | 9dpa | 569.8307813 | 655.7737928 | 612.8022871 | 0.202988063 |
| homeostatic | 9dpa | 839.9885506 | 1017.907581 | 928.9480658 | 0.2767163 |
| homeostatic | 9dpa | 32.53150263 | 61.44796098 | 46.98973181 | 0.921914146 |
| homeostatic | 9dpa | 40.30429472 | 28.1529623 | 34.22862851 | -0.514020379 |
| homeostatic | 9dpa | 92.51800106 | 35.96414271 | 64.24107189 | -1.363007411 |
| homeostatic | 9dpa | 39.4154907 | 86.05071174 | 62.73310122 | 1.120533999 |
| homeostatic | 9dpa | 92.8595288 | 62.06629564 | 77.46291222 | -0.58213049 |
| homeostatic | 9dpa | 497.3318839 | 597.3065708 | 547.3192273 | 0.265527301 |
| homeostatic | 9dpa | 4514.726183 | 5215.798847 | 4865.262515 | 0.208333175 |
| homeostatic | 9dpa | 353.8385675 | 280.9728322 | 317.4056998 | -0.336120298 |
| homeostatic | 9dpa | 582.5881579 | 641.3311021 | 611.95963 | 0.143596305 |
| homeostatic | 9dpa | 424.7467901 | 481.7242953 | 453.2355427 | 0.177170824 |
| homeostatic | 9dpa | 273.6062585 | 226.7124532 | 250.1593558 | -0.27330938 |
| homeostatic | 9dpa | 274.5037188 | 316.5583102 | 295.5310145 | 0.211203852 |
| homeostatic | 9dpa | 70.8960252 | 8.014396394 | 39.4552108 | -3.13576694 |
| homeostatic | 9dpa | 541.9058613 | 487.6445395 | 514.7752004 | -0.152388935 |
| homeostatic | 9dpa | 40.08475775 | 29.2341612 | 34.65945947 | -0.453197935 |
| homeostatic | 9dpa | 34.90721909 | 52.41790217 | 43.66256063 | 0.57747099 |
| homeostatic | 9dpa | 1778.050717 | 1630.917191 | 1704.483954 | -0.125313449 |
| homeostatic | 9dpa | 589.4410318 | 660.749586 | 625.0953089 | 0.16419284 |
| homeostatic | 9dpa | 175.7914066 | 146.2334745 | 161.0124405 | -0.263142641 |
| homeostatic | 9dpa | 19.74242353 | 76.21607693 | 47.97925023 | 1.947393861 |
| homeostatic | 9dpa | 82.4433605 | 31.43194154 | 56.93765102 | -1.395348831 |
| homeostatic | 9dpa | 54.45122739 | 31.13159682 | 42.79141211 | -0.79843041 |
| homeostatic | 9dpa | 79.32870689 | 91.13308073 | 85.23089381 | 0.200936164 |
| homeostatic | 9dpa | 63.21098422 | 45.78529721 | 54.49814072 | -0.465578433 |

| | | | | | |
|---|---|---|---|---|---|
| homeostatic | 9dpa | 170.3922948 | 84.68442055 | 127.5383577 | -1.008344167 |
| homeostatic | 9dpa | 5753.602286 | 6285.415192 | 6019.508739 | 0.127907753 |
| homeostatic | 9dpa | 427.8587476 | 276.7026811 | 352.2807144 | -0.627766506 |
| homeostatic | 9dpa | 43.45686768 | 16.74428335 | 30.10057551 | -1.361869683 |
| homeostatic | 9dpa | 35.45286331 | 57.12210873 | 46.28748602 | 0.692775857 |
| homeostatic | 9dpa | 89.7384109 | 65.89663799 | 77.81752444 | -0.43964162 |
| homeostatic | 9dpa | 19.9866551 | 37.49495919 | 28.74080714 | 0.91077129 |
| homeostatic | 9dpa | 120.3964455 | 49.24377934 | 84.82011244 | -1.289371275 |
| homeostatic | 9dpa | 57.31019619 | 86.93209733 | 72.12114676 | 0.59840034 |
| homeostatic | 9dpa | 1268.122309 | 1148.552981 | 1208.337645 | -0.141348 |
| homeostatic | 9dpa | 54.56838072 | 95.5105363 | 75.03945851 | 0.809024299 |
| homeostatic | 9dpa | 246.6438171 | 192.5547827 | 219.5992999 | -0.359173383 |
| homeostatic | 9dpa | 425.8816508 | 502.1599817 | 464.0208162 | 0.24135941 |
| homeostatic | 9dpa | 343.7012906 | 439.7885563 | 391.7449234 | 0.357420244 |
| homeostatic | 9dpa | 91.87441825 | 36.66868751 | 64.27155288 | -1.320480998 |
| homeostatic | 9dpa | 184.2028596 | 129.9918859 | 157.0973727 | -0.503425914 |
| homeostatic | 9dpa | 447.2097128 | 482.1098687 | 464.6597907 | 0.111514216 |
| homeostatic | 9dpa | 88.6603666 | 31.65184425 | 60.15610543 | -1.488375072 |
| homeostatic | 9dpa | 57.2713788 | 70.62226251 | 63.94682066 | 0.305624715 |
| homeostatic | 9dpa | 574.6851167 | 755.5757016 | 665.1304092 | 0.395763028 |
| homeostatic | 9dpa | 111.6299825 | 73.3053151 | 92.46764882 | -0.598373392 |
| homeostatic | 9dpa | 1231.397844 | 1396.170453 | 1313.784148 | 0.180453846 |
| homeostatic | 9dpa | 3.882680577 | 36.26401737 | 20.07334898 | 3.226824665 |
| homeostatic | 9dpa | 112.2332409 | 62.47983299 | 87.35653697 | -0.848190047 |
| homeostatic | 9dpa | 144.1432818 | 83.57920555 | 113.8612437 | -0.785146995 |
| homeostatic | 9dpa | 76.95509782 | 63.92796368 | 70.44153075 | -0.265692953 |
| homeostatic | 9dpa | 860.0193783 | 970.0127534 | 915.0160658 | 0.173115823 |
| homeostatic | 9dpa | 318.0098689 | 273.4762265 | 295.7430477 | -0.218185425 |
| homeostatic | 9dpa | 81.05076188 | 69.60453555 | 75.32764871 | -0.209325846 |
| homeostatic | 9dpa | 57.55954643 | 27.54108296 | 42.55031469 | -1.070886353 |
| homeostatic | 9dpa | 55.45244887 | 111.8857976 | 83.66912323 | 1.013433678 |
| homeostatic | 9dpa | 698.2339652 | 784.8021545 | 741.5180598 | 0.165918171 |
| homeostatic | 9dpa | 83.61631676 | 70.21182315 | 76.91406995 | -0.266672057 |
| homeostatic | 9dpa | 71.40895539 | 50.75870307 | 61.08382923 | -0.504270061 |
| homeostatic | 9dpa | 300.4354502 | 328.276258 | 314.3558541 | 0.129955903 |
| homeostatic | 9dpa | 108.037976 | 77.00936481 | 92.52367041 | -0.485009996 |
| homeostatic | 9dpa | 1682.9241 | 1876.080845 | 1779.502472 | 0.157495711 |
| homeostatic | 9dpa | 1128.113162 | 1282.271986 | 1205.192574 | 0.183384836 |
| homeostatic | 9dpa | 57.6986416 | 48.43689944 | 53.06777052 | -0.264501792 |
| homeostatic | 9dpa | 363.0920139 | 281.9257021 | 322.508858 | -0.364402351 |
| homeostatic | 9dpa | 24.75630024 | 61.10282781 | 42.92956403 | 1.306788728 |
| homeostatic | 9dpa | 36.68814426 | 45.7453611 | 41.21675268 | 0.312372687 |
| homeostatic | 9dpa | 38.49673984 | 29.51414008 | 34.00543996 | -0.36919386 |
| homeostatic | 9dpa | 207.0750318 | 237.8912071 | 222.4831194 | 0.198606624 |
| homeostatic | 9dpa | 580.9968966 | 626.4194947 | 603.7081956 | 0.110622554 |

| | | | | | |
|---|---|---|---|---|---|
| homeostatic | 9dpa | 45.10553312 | 71.26646385 | 58.18599849 | 0.660565361 |
| homeostatic | 9dpa | 33.1010148 | 25.4843637 | 29.29268925 | -0.366241369 |
| homeostatic | 9dpa | 50.77711826 | 62.04584861 | 56.41148344 | 0.273930299 |
| homeostatic | 9dpa | 10.16825474 | 40.84002293 | 25.50413884 | 2.002651202 |
| homeostatic | 9dpa | 2005.729421 | 2322.815018 | 2164.27222 | 0.21247179 |
| homeostatic | 9dpa | 180.7232354 | 140.9553766 | 160.839306 | -0.358716217 |
| homeostatic | 9dpa | 191.6161703 | 156.7689573 | 174.1925638 | -0.29313551 |
| homeostatic | 9dpa | 73.49422474 | 129.2734894 | 101.3838571 | 0.812888324 |
| homeostatic | 9dpa | 548.8599462 | 602.5408569 | 575.7004015 | 0.131724472 |
| homeostatic | 9dpa | 165.481707 | 184.7793438 | 175.1305254 | 0.150484636 |
| homeostatic | 9dpa | 84.05731538 | 66.98244846 | 75.51988192 | -0.32024631 |
| homeostatic | 9dpa | 28.05681377 | 12.38876799 | 20.22279088 | -1.169491028 |
| homeostatic | 9dpa | 38.89814243 | 67.26749074 | 53.08281658 | 0.792427911 |
| homeostatic | 9dpa | 32.94317917 | 10.64554678 | 21.79436298 | -1.633133579 |
| homeostatic | 9dpa | 123.8353447 | 147.055566 | 135.4454553 | 0.249704432 |
| homeostatic | 9dpa | 178.2402214 | 221.7251643 | 199.9826929 | 0.30945504 |
| homeostatic | 9dpa | 143.0384459 | 360.1149949 | 251.5767204 | 1.331912837 |
| homeostatic | 9dpa | 162.0479176 | 108.4710912 | 135.2595044 | -0.581080673 |
| homeostatic | 9dpa | 70.21436745 | 49.23071203 | 59.72253974 | -0.521791421 |
| homeostatic | 9dpa | 65.66025431 | 7.513496619 | 36.58687546 | -3.117689408 |
| homeostatic | 9dpa | 828.603909 | 886.7658895 | 857.6848993 | 0.09606723 |
| homeostatic | 9dpa | 37.79287504 | 58.53928 | 48.16607752 | 0.635566919 |
| homeostatic | 9dpa | 927.0931259 | 1000.893206 | 963.993166 | 0.111852031 |
| homeostatic | 9dpa | 398.6762591 | 350.7852277 | 374.7307434 | -0.181344275 |
| homeostatic | 9dpa | 8.607916674 | 33.23402058 | 20.92096863 | 1.951440873 |
| homeostatic | 9dpa | 127.7794863 | 149.702552 | 138.7410192 | 0.224668783 |
| homeostatic | 9dpa | 224.0585439 | 127.1159823 | 175.5872631 | -0.81711951 |
| homeostatic | 9dpa | 111.5135039 | 89.2350592 | 100.3742816 | -0.324213839 |
| homeostatic | 9dpa | 26.75293214 | 34.79356695 | 30.77324955 | 0.393440423 |
| homeostatic | 9dpa | 21.2092886 | 80.65324583 | 50.93126721 | 1.927470559 |
| homeostatic | 9dpa | 99.20579673 | 147.4545733 | 123.330185 | 0.569174036 |
| homeostatic | 9dpa | 111.8094812 | 57.97084113 | 84.89016115 | -0.941559183 |
| homeostatic | 9dpa | 218.3986982 | 88.15152526 | 153.2751117 | -1.306591682 |
| homeostatic | 9dpa | 41.1323486 | 27.66091053 | 34.39662956 | -0.5598146 |
| homeostatic | 9dpa | 73.51910271 | 53.30400149 | 63.4115521 | -0.46640294 |
| homeostatic | 9dpa | 36.90399129 | 26.71481041 | 31.80940085 | -0.465173868 |
| homeostatic | 9dpa | 120.5819563 | 45.08190795 | 82.83193213 | -1.417702115 |
| homeostatic | 9dpa | 75.52763057 | 112.6623318 | 94.09498117 | 0.572272805 |
| homeostatic | 9dpa | 575.2888658 | 506.2197223 | 540.754294 | -0.187421664 |
| homeostatic | 9dpa | 1408.293621 | 1792.415896 | 1600.354759 | 0.348052059 |
| homeostatic | 9dpa | 291.5247131 | 367.2888613 | 329.4067872 | 0.333489743 |
| homeostatic | 9dpa | 9523.016805 | 8574.496363 | 9048.756584 | -0.151551229 |
| homeostatic | 9dpa | 62.11539642 | 11.02700825 | 36.57120233 | -2.49122863 |
| homeostatic | 9dpa | 34.07034607 | 24.88303165 | 29.47668886 | -0.448878749 |
| homeostatic | 9dpa | 90.06919259 | 10.15236068 | 50.11077664 | -3.150376018 |

| | | | | | |
|---|---|---|---|---|---|
| homeostatic | 9dpa | 7134.437968 | 5747.754495 | 6441.096232 | -0.311799543 |
| homeostatic | 9dpa | 35.23436436 | 22.87638929 | 29.05537683 | -0.641828234 |
| homeostatic | 9dpa | 105.8369435 | 82.88039221 | 94.35866785 | -0.348303303 |
| homeostatic | 9dpa | 156.7374668 | 198.8796215 | 177.8085441 | 0.347478706 |
| homeostatic | 9dpa | 465.523872 | 402.5601227 | 434.0419973 | -0.207759922 |
| homeostatic | 9dpa | 25.90094684 | 48.95919259 | 37.43006971 | 0.918021569 |
| homeostatic | 9dpa | 170.5949545 | 150.0011209 | 160.2980377 | -0.187706789 |
| homeostatic | 9dpa | 241.2671971 | 207.3669474 | 224.3170722 | -0.218229889 |
| homeostatic | 9dpa | 8418.892784 | 8844.450765 | 8631.671774 | 0.071347117 |
| homeostatic | 9dpa | 40.14324513 | 53.69413416 | 46.91868965 | 0.405474656 |
| homeostatic | 9dpa | 262.5731065 | 224.0910651 | 243.3320858 | -0.225746366 |
| homeostatic | 9dpa | 127.5533001 | 76.46077059 | 102.0070353 | -0.74326619 |
| homeostatic | 9dpa | 118.8004519 | 149.8575231 | 134.3289875 | 0.336538352 |
| homeostatic | 9dpa | 2832.388401 | 1116.428568 | 1974.408485 | -1.343260031 |
| homeostatic | 9dpa | 477.1217974 | 541.6552205 | 509.3885089 | 0.187499472 |
| homeostatic | 9dpa | 52.49583058 | 80.81410555 | 66.65496807 | 0.615713815 |
| homeostatic | 9dpa | 392.3160415 | 468.3051547 | 430.3105981 | 0.257412342 |
| homeostatic | 9dpa | 169.2972191 | 211.8790359 | 190.5881275 | 0.32859145 |
| homeostatic | 9dpa | 834.3594713 | 976.5806704 | 905.4700709 | 0.227320257 |
| homeostatic | 9dpa | 47.66637638 | 74.87743002 | 61.2719032 | 0.661514879 |
| homeostatic | 9dpa | 157.3333825 | 57.12844161 | 107.2309121 | -1.461462243 |
| homeostatic | 9dpa | 18966.99005 | 21699.10027 | 20333.04516 | 0.19410355 |
| homeostatic | 9dpa | 157.9310375 | 137.6483746 | 147.789706 | -0.200788198 |
| homeostatic | 9dpa | 25.60086095 | 34.94976614 | 30.27531354 | 0.451965625 |
| homeostatic | 9dpa | 110.6972558 | 65.93943161 | 88.31834372 | -0.746907246 |
| homeostatic | 9dpa | 511.6960188 | 420.7886374 | 466.2423281 | -0.280124599 |
| homeostatic | 9dpa | 190.3856556 | 297.4572991 | 243.9214773 | 0.64223738 |
| homeostatic | 9dpa | 53.16207912 | 41.48638078 | 47.32422995 | -0.355682083 |
| homeostatic | 9dpa | 48.18809811 | 29.25685523 | 38.72247667 | -0.7216793 |
| homeostatic | 9dpa | 211.0524516 | 172.0857948 | 191.5691232 | -0.295973414 |
| homeostatic | 9dpa | 111.0209193 | 12.22392832 | 61.62242382 | -3.188136616 |
| homeostatic | 9dpa | 25.21051014 | 17.43528822 | 21.32289918 | -0.539099006 |
| homeostatic | 9dpa | 83.77276417 | 67.22091598 | 75.49684007 | -0.311872355 |
| homeostatic | 9dpa | 7459.93835 | 6404.774287 | 6932.356319 | -0.219832464 |
| homeostatic | 9dpa | 52.35307985 | 30.3426268 | 41.34785333 | -0.781723865 |
| homeostatic | 9dpa | 32.32370947 | 5.723891929 | 19.0238007 | -2.492818093 |
| homeostatic | 9dpa | 184.4041734 | 135.9148815 | 160.1595275 | -0.440132347 |
| homeostatic | 9dpa | 61.60643128 | 48.47486961 | 55.04065045 | -0.349912862 |
| homeostatic | 9dpa | 55.51568444 | 71.00925783 | 63.26247114 | 0.358858036 |
| homeostatic | 9dpa | 42.22284784 | 7.563261034 | 24.89305444 | -2.474699597 |
| homeostatic | 9dpa | 445.2587094 | 409.5564168 | 427.4075631 | -0.123391102 |
| homeostatic | 9dpa | 169.3765885 | 209.2340711 | 189.3053298 | 0.30493365 |
| homeostatic | 9dpa | 32.49105848 | 60.15045659 | 46.32075753 | 0.881761392 |
| homeostatic | 9dpa | 208.8496667 | 274.6783965 | 241.7640316 | 0.396333638 |
| homeostatic | 9dpa | 34.98062483 | 65.34879836 | 50.16471159 | 0.905908684 |

| | | | | | |
|---|---|---|---|---|---|
| homeostatic | 9dpa | 34.07664354 | 23.28654035 | 28.68159194 | -0.558008798 |
| homeostatic | 9dpa | 80.86171966 | 22.77149906 | 51.81660936 | -1.82471578 |
| homeostatic | 9dpa | 43.65600258 | 30.35821543 | 37.00710901 | -0.540292984 |
| homeostatic | 9dpa | 11.12854821 | 58.10885533 | 34.61870177 | 2.386996763 |
| homeostatic | 9dpa | 115.0177465 | 151.6240289 | 133.3208877 | 0.394740424 |
| homeostatic | 9dpa | 447.7653746 | 510.2437042 | 479.0045394 | 0.191830487 |
| homeostatic | 9dpa | 45.38769788 | 65.56478548 | 55.47624168 | 0.527906455 |
| homeostatic | 9dpa | 43.61389882 | 30.21886324 | 36.91638103 | -0.537642392 |
| homeostatic | 9dpa | 563.0938902 | 495.268566 | 529.1812281 | -0.182693765 |
| homeostatic | 9dpa | 863.8251311 | 751.7448488 | 807.78499 | -0.200244441 |
| homeostatic | 9dpa | 57.15871178 | 152.6365891 | 104.8976504 | 1.416938094 |
| homeostatic | 9dpa | 1554.560776 | 1379.126125 | 1466.843451 | -0.172460251 |
| homeostatic | 9dpa | 20.03920444 | 56.83841596 | 38.4388102 | 1.497917217 |
| homeostatic | 9dpa | 70.59356669 | 39.90693933 | 55.25025301 | -0.814812897 |
| homeostatic | 9dpa | 241.5216345 | 214.2286505 | 227.8751425 | -0.181151379 |
| homeostatic | 9dpa | 41.48928722 | 63.92895233 | 52.70911978 | 0.61602797 |
| homeostatic | 9dpa | 29.54521551 | 12.86324172 | 21.20422861 | -1.189445191 |
| homeostatic | 9dpa | 46.60630108 | 64.34516926 | 55.47573517 | 0.473725192 |
| homeostatic | 9dpa | 42.86372922 | 18.26571088 | 30.56472005 | -1.22916296 |
| homeostatic | 9dpa | 98.42704296 | 130.3805482 | 114.4037956 | 0.408908754 |
| homeostatic | 9dpa | 90.93162335 | 35.05377538 | 62.99269937 | -1.374231752 |
| homeostatic | 9dpa | 88.54602902 | 103.1172376 | 95.8316333 | 0.225848902 |
| homeostatic | 9dpa | 801.4186536 | 846.9427061 | 824.1806799 | 0.081512412 |
| homeostatic | 9dpa | 89.80687765 | 33.73097799 | 61.76892782 | -1.406763178 |
| homeostatic | 9dpa | 42.72324955 | 55.53026266 | 49.12675611 | 0.37482571 |
| homeostatic | 9dpa | 370.9278464 | 558.9302825 | 464.9290645 | 0.592878375 |
| homeostatic | 9dpa | 84.94305739 | 67.14663633 | 76.04484686 | -0.349161032 |
| homeostatic | 9dpa | 44.01815401 | 31.4041431 | 37.71114856 | -0.475492043 |
| homeostatic | 9dpa | 1626.673555 | 1679.959985 | 1653.31677 | 0.045890125 |
| homeostatic | 9dpa | 499.7080731 | 361.4314421 | 430.5697576 | -0.468695298 |
| homeostatic | 9dpa | 20.54823515 | 3.506298422 | 12.02726679 | -2.521849219 |
| homeostatic | 9dpa | 74.56056956 | 18.69518258 | 46.62787607 | -1.999276357 |
| homeostatic | 9dpa | 90.24913731 | 102.9111542 | 96.58014575 | 0.194731331 |
| homeostatic | 9dpa | 2043.139524 | 2811.028018 | 2427.083771 | 0.460315968 |
| homeostatic | 9dpa | 67.64638649 | 82.43342721 | 75.03990685 | 0.289862919 |
| homeostatic | 9dpa | 41.30376211 | 33.65339197 | 37.47857704 | -0.301977845 |
| homeostatic | 9dpa | 118.8263078 | 88.15067277 | 103.4884903 | -0.432930017 |
| homeostatic | 9dpa | 148.5225866 | 26.88162124 | 87.70210391 | -2.461761136 |
| homeostatic | 9dpa | 33.9194953 | 6.117395464 | 20.01844538 | -2.46307881 |
| homeostatic | 9dpa | 144.4512589 | 334.3041565 | 239.3777077 | 1.210918601 |
| homeostatic | 9dpa | 1143.069571 | 1069.043561 | 1106.056566 | -0.098932267 |
| homeostatic | 9dpa | 95.90967097 | 142.0064476 | 118.9580593 | 0.56419439 |
| homeostatic | 9dpa | 95.90967097 | 142.0064476 | 118.9580593 | 0.56419439 |
| homeostatic | 9dpa | 29.63479957 | 16.45790294 | 23.04635125 | -0.840585255 |
| homeostatic | 9dpa | 72.29848567 | 134.4840892 | 103.3912874 | 0.893961479 |

| | | | | | |
|---|---|---|---|---|---|
| homeostatic | 9dpa | 509.2569028 | 449.013733 | 479.1353179 | -0.177849388 |
| homeostatic | 9dpa | 14.16779389 | 81.59165665 | 47.87972527 | 2.527178377 |
| homeostatic | 9dpa | 51.30920537 | 26.8832743 | 39.09623983 | -0.936415086 |
| homeostatic | 9dpa | 51.30920537 | 26.8832743 | 39.09623983 | -0.936415086 |
| homeostatic | 9dpa | 49.81971067 | 38.27245439 | 44.04608253 | -0.371678509 |
| homeostatic | 9dpa | 152.3091998 | 178.2927058 | 165.3009528 | 0.222575251 |
| homeostatic | 9dpa | 55.76774834 | 46.89484155 | 51.33129495 | -0.26124181 |
| homeostatic | 9dpa | 1957.269154 | 1772.189956 | 1864.729555 | -0.14347549 |
| homeostatic | 9dpa | 35.48346163 | 51.31554473 | 43.39950318 | 0.531908831 |
| homeostatic | 9dpa | 93.77343088 | 162.7370007 | 128.2552158 | 0.791799682 |
| homeostatic | 9dpa | 196.0861713 | 144.9770301 | 170.5316007 | -0.435643364 |
| homeostatic | 9dpa | 920.124844 | 849.0903579 | 884.6076009 | -0.112910965 |
| homeostatic | 9dpa | 153.7039524 | 219.1325648 | 186.4182586 | 0.511525551 |
| homeostatic | 9dpa | 48.61617004 | 20.45332784 | 34.53474894 | -1.24079966 |
| homeostatic | 9dpa | 118.5974367 | 79.94837711 | 99.2729069 | -0.563174186 |
| homeostatic | 9dpa | 147.7132912 | 89.45876677 | 118.586029 | -0.724437403 |
| homeostatic | 9dpa | 401.2192361 | 359.4072711 | 380.3132536 | -0.164022258 |
| homeostatic | 9dpa | 148.2067866 | 167.0234561 | 157.6151213 | 0.1718589 |
| homeostatic | 9dpa | 45.5046567 | 33.08687139 | 39.29576404 | -0.46218979 |
| homeostatic | 9dpa | 11.32949067 | 30.29273354 | 20.81111211 | 1.422166451 |
| homeostatic | 9dpa | 134.5918672 | 103.1673698 | 118.8796185 | -0.385981083 |
| homeostatic | 9dpa | 76.85898821 | 38.68627368 | 57.77263095 | -0.997156812 |
| homeostatic | 9dpa | 15.24524309 | 54.87848963 | 35.06186636 | 1.848213145 |
| homeostatic | 9dpa | 110.2667355 | 156.7632765 | 133.515006 | 0.505568981 |
| homeostatic | 9dpa | 681.2318441 | 783.5452147 | 732.3885294 | 0.20323016 |
| homeostatic | 9dpa | 97.66562549 | 140.9714491 | 119.3185373 | 0.530195128 |
| homeostatic | 9dpa | 38.83143008 | 14.13782278 | 26.48462643 | -1.453587575 |
| homeostatic | 9dpa | 2241.913729 | 2113.583754 | 2177.748742 | -0.085964702 |
| homeostatic | 9dpa | 26.31659586 | 40.10568067 | 33.21113826 | 0.61342067 |
| homeostatic | 9dpa | 49.10785593 | 22.82049464 | 35.96417529 | -1.099108968 |
| homeostatic | 9dpa | 79.32272174 | 62.46892824 | 70.89582499 | -0.350967094 |
| homeostatic | 9dpa | 42.18580475 | 15.4523083 | 28.81905652 | -1.457601026 |
| homeostatic | 9dpa | 43.95084628 | 123.0009772 | 83.47591175 | 1.484986824 |
| homeostatic | 9dpa | 58.00852339 | 33.49791902 | 45.75322121 | -0.796102914 |
| homeostatic | 9dpa | 83.96863654 | 64.54098571 | 74.25481112 | -0.364525387 |
| homeostatic | 9dpa | 669.8245513 | 871.8130538 | 770.8188026 | 0.380840958 |
| homeostatic | 9dpa | 136.5517241 | 95.66938611 | 116.1105551 | -0.512939766 |
| homeostatic | 9dpa | 77.92303693 | 67.98119216 | 72.95211455 | -0.201921589 |
| homeostatic | 9dpa | 35.24019062 | 27.15829052 | 31.19924057 | -0.382484821 |
| homeostatic | 9dpa | 66.5518861 | 26.59754838 | 46.57471724 | -1.316197737 |
| homeostatic | 9dpa | 30.66970229 | 23.8806732 | 27.27518775 | -0.373313575 |
| homeostatic | 9dpa | 130.113055 | 97.71407613 | 113.9135656 | -0.408512329 |
| homeostatic | 9dpa | 56.85821337 | 75.62512279 | 66.24166808 | 0.414117212 |
| homeostatic | 9dpa | 33.11915235 | 26.379214 | 29.74918318 | -0.326121749 |
| homeostatic | 9dpa | 88.16361538 | 46.56305001 | 67.36333269 | -0.927294076 |

| | | | | | |
|---|---|---|---|---|---|
| homeostatic | 9dpa | 2380.849331 | 2481.154537 | 2431.001934 | 0.060554135 |
| homeostatic | 9dpa | 176.8670485 | 257.9240894 | 217.395569 | 0.544083847 |
| homeostatic | 9dpa | 38.84713085 | 20.61209911 | 29.72961498 | -0.925251708 |
| homeostatic | 9dpa | 13429.39805 | 11314.33137 | 12371.86471 | -0.247223083 |
| homeostatic | 9dpa | 47.91898809 | 12.08735714 | 30.00317261 | -1.994065221 |
| homeostatic | 9dpa | 654.0561268 | 751.5542692 | 702.805198 | 0.200347826 |
| homeostatic | 9dpa | 164.8869258 | 136.8424394 | 150.8646826 | -0.268970368 |
| homeostatic | 9dpa | 243.9363468 | 225.4643156 | 234.7003312 | -0.118335341 |
| homeostatic | 9dpa | 269.6727739 | 248.7329254 | 259.2028497 | -0.116118618 |
| homeostatic | 9dpa | 145.3937603 | 57.54487824 | 101.4693192 | -1.336693837 |
| homeostatic | 9dpa | 302.9165727 | 339.6433492 | 321.279961 | 0.160509 |
| homeostatic | 9dpa | 23.75155135 | 37.4778935 | 30.61472243 | 0.664493413 |
| homeostatic | 9dpa | 47.56213901 | 38.10899687 | 42.83556794 | -0.336382024 |
| homeostatic | 9dpa | 146.8629162 | 164.8481846 | 155.8555504 | 0.168319235 |
| homeostatic | 9dpa | 134.8300742 | 15.59193563 | 75.21100491 | -3.112032278 |
| homeostatic | 9dpa | 39.74563058 | 27.83529855 | 33.79046456 | -0.513791781 |
| homeostatic | 9dpa | 1428.931615 | 1345.186363 | 1387.058989 | -0.083862514 |
| homeostatic | 9dpa | 10.97143258 | 37.13288808 | 24.05216033 | 1.75373191 |
| homeostatic | 9dpa | 34.07249632 | 87.23815447 | 60.6553254 | 1.358321191 |
| homeostatic | 9dpa | 67.08227339 | 56.87546679 | 61.97887009 | -0.249830387 |
| homeostatic | 9dpa | 37.9837204 | 26.66003285 | 32.32187662 | -0.516451286 |
| homeostatic | 9dpa | 66.70282553 | 34.84519857 | 50.77401205 | -0.941333243 |
| homeostatic | 9dpa | 440.9882602 | 336.2083585 | 388.5983093 | -0.390851134 |
| homeostatic | 9dpa | 44.50056177 | 57.50361092 | 51.00208635 | 0.357214891 |
| homeostatic | 9dpa | 87.88368586 | 21.36510137 | 54.62439362 | -2.035490067 |
| homeostatic | 9dpa | 34.85227265 | 28.05652216 | 31.45439741 | -0.32045862 |
| homeostatic | 9dpa | 73.40285566 | 44.98442475 | 59.19364021 | -0.718258745 |
| homeostatic | 9dpa | 75.5742174 | 5.008997746 | 40.29160757 | -3.906425311 |
| homeostatic | 9dpa | 147.9634412 | 128.229288 | 138.0963646 | -0.213580346 |
| homeostatic | 9dpa | 15.68447907 | 26.02798384 | 20.85623146 | 0.725038001 |
| homeostatic | 9dpa | 152.2679411 | 39.00497962 | 95.63646036 | -1.963145475 |
| homeostatic | 9dpa | 1578.1947 | 1762.166743 | 1670.180721 | 0.160573467 |
| homeostatic | 9dpa | 46.33403266 | 84.86816335 | 65.60109801 | 0.871253098 |
| homeostatic | 9dpa | 83.65822796 | 43.78710675 | 63.72266735 | -0.926881771 |
| homeostatic | 9dpa | 30.61930851 | 78.78411192 | 54.70171021 | 1.364379956 |
| homeostatic | 9dpa | 326.3026364 | 414.6704296 | 370.486533 | 0.34602418 |
| homeostatic | 9dpa | 30.59594615 | 9.343059787 | 19.96950297 | -1.70034393 |
| homeostatic | 9dpa | 170.3575599 | 58.58738964 | 114.4724748 | -1.537057219 |
| homeostatic | 9dpa | 88.39007819 | 73.7409101 | 81.06549415 | -0.265510826 |
| homeostatic | 9dpa | 7732.23968 | 8197.975941 | 7965.10781 | 0.084581128 |
| homeostatic | 9dpa | 134.2797416 | 113.2590705 | 123.769406 | -0.246698051 |
| homeostatic | 9dpa | 739.1771204 | 798.3332716 | 768.755196 | 0.108763561 |
| homeostatic | 9dpa | 529.2105025 | 568.450546 | 548.8305243 | 0.108432419 |
| homeostatic | 9dpa | 237.3435398 | 286.7689362 | 262.056238 | 0.275345704 |
| homeostatic | 9dpa | 57.46774429 | 10.20112402 | 33.83443416 | -2.497273472 |

| | | | | | |
|---|---|---|---|---|---|
| homeostatic | 9dpa | 24.17811709 | 34.58330598 | 29.38071153 | 0.505275185 |
| homeostatic | 9dpa | 740.0433037 | 553.3410684 | 646.692186 | -0.41889118 |
| homeostatic | 9dpa | 857.1833393 | 809.9913931 | 833.5873662 | -0.078989403 |
| homeostatic | 9dpa | 1104.975152 | 939.6961003 | 1022.335626 | -0.232835791 |
| homeostatic | 9dpa | 31.08747184 | 45.33110994 | 38.20929089 | 0.535657399 |
| homeostatic | 9dpa | 56.9849615 | 21.50643352 | 39.24569751 | -1.402293661 |
| homeostatic | 9dpa | 117.177373 | 134.2830514 | 125.7302122 | 0.185104016 |
| homeostatic | 9dpa | 133.4201356 | 67.50954246 | 100.464839 | -0.98645045 |
| homeostatic | 9dpa | 59.33107201 | 73.34629177 | 66.33868189 | 0.310622683 |
| homeostatic | 9dpa | 87.57872526 | 36.19157593 | 61.8851506 | -1.278974577 |
| homeostatic | 9dpa | 198.4192995 | 216.4296537 | 207.4244766 | 0.125082651 |
| homeostatic | 9dpa | 52856.5311 | 45139.84318 | 48998.18714 | -0.227648141 |
| homeostatic | 9dpa | 45.70455742 | 113.136956 | 79.42075673 | 1.306826933 |
| homeostatic | 9dpa | 86.66134713 | 61.88113156 | 74.27123934 | -0.482361132 |
| homeostatic | 9dpa | 108.0732424 | 95.95759016 | 102.0154163 | -0.176820569 |
| homeostatic | 9dpa | 37.26119779 | 46.3405359 | 41.80086684 | 0.317438939 |
| homeostatic | 9dpa | 377.7444881 | 147.4707314 | 262.6076097 | -1.355927027 |
| homeostatic | 9dpa | 24.29342266 | 2.598655938 | 13.4460393 | -3.223683379 |
| homeostatic | 9dpa | 23.63432948 | 9.731111073 | 16.68272028 | -1.276660353 |
| homeostatic | 9dpa | 154.9312288 | 42.47768674 | 98.70445776 | -1.864486824 |
| homeostatic | 9dpa | 43.43031761 | 25.52303704 | 34.47667733 | -0.769218608 |
| homeostatic | 9dpa | 20.19342188 | 45.95141054 | 33.07241621 | 1.181389503 |
| homeostatic | 9dpa | 259.4791817 | 407.5761295 | 333.5276556 | 0.650852186 |
| homeostatic | 9dpa | 259.4791817 | 407.5761295 | 333.5276556 | 0.650852186 |
| homeostatic | 9dpa | 259.4791817 | 407.5761295 | 333.5276556 | 0.650852186 |
| homeostatic | 9dpa | 3368.988681 | 3896.819678 | 3632.904179 | 0.209791327 |
| homeostatic | 9dpa | 25.06144486 | 41.43845598 | 33.24995042 | 0.727492928 |
| homeostatic | 9dpa | 278.7441338 | 374.8070674 | 326.7756006 | 0.42590459 |
| homeostatic | 9dpa | 194.4672081 | 113.175579 | 153.8213936 | -0.778597839 |
| homeostatic | 9dpa | 105.9032139 | 126.7159432 | 116.3095786 | 0.256822522 |
| homeostatic | 9dpa | 58.9476761 | 33.6495571 | 46.2986166 | -0.803778303 |
| homeostatic | 9dpa | 62.20344379 | 43.4379075 | 52.82067564 | -0.507451525 |
| homeostatic | 9dpa | 46.73835599 | 31.69500271 | 39.21667935 | -0.560855147 |
| homeostatic | 9dpa | 177.8800912 | 196.4167385 | 187.1484149 | 0.1464169 |
| homeostatic | 9dpa | 1891.968035 | 2190.747667 | 2041.357851 | 0.211750194 |
| homeostatic | 9dpa | 111.729512 | 73.0343162 | 92.38191412 | -0.608314139 |
| homeostatic | 9dpa | 31.71750833 | 59.30510081 | 45.51130457 | 0.902401117 |
| homeostatic | 9dpa | 39.82338221 | 24.12395005 | 31.97366613 | -0.726184744 |
| homeostatic | 9dpa | 35.48657952 | 19.01257968 | 27.2495796 | -0.897028813 |
| homeostatic | 9dpa | 179.4268426 | 387.9765972 | 283.7017199 | 1.112831626 |
| homeostatic | 9dpa | 334.6328867 | 368.3003134 | 351.4666 | 0.143685839 |
| homeostatic | 9dpa | 110.6482328 | 62.48712573 | 86.56767925 | -0.826313331 |
| homeostatic | 9dpa | 46.37101518 | 27.61321844 | 36.99211681 | -0.74856386 |
| homeostatic | 9dpa | 63.20097821 | 45.74427472 | 54.47262646 | -0.482834932 |
| homeostatic | 9dpa | 211.9140957 | 154.3832313 | 183.1486635 | -0.456040357 |

| | | | | | |
|---|---|---|---|---|---|
| homeostatic | 9dpa | 25.33877872 | 64.53809737 | 44.93843804 | 1.349553229 |
| homeostatic | 9dpa | 43.04447926 | 17.96893579 | 30.50670752 | -1.247797454 |
| homeostatic | 9dpa | 45.34352745 | 65.1034106 | 55.22346902 | 0.517437475 |
| homeostatic | 9dpa | 399.4820518 | 307.0331305 | 353.2575911 | -0.378020892 |
| homeostatic | 9dpa | 85.36747917 | 66.06899076 | 75.71823497 | -0.369386416 |
| homeostatic | 9dpa | 89.05868186 | 65.56333695 | 77.3110094 | -0.433609231 |
| homeostatic | 9dpa | 31.17977611 | 41.03865023 | 36.10921317 | 0.403968416 |
| homeostatic | 9dpa | 35.18259226 | 60.88381333 | 48.0332028 | 0.783624619 |
| homeostatic | 9dpa | 107.4943388 | 45.28655277 | 76.3904458 | -1.244345716 |
| homeostatic | 9dpa | 608.4571613 | 530.3854416 | 569.4213015 | -0.19476227 |
| homeostatic | 9dpa | 693.9297514 | 755.08303 | 724.5063907 | 0.121902886 |
| homeostatic | 9dpa | 28.98497646 | 48.68633312 | 38.83565479 | 0.742713068 |
| homeostatic | 9dpa | 77.49372803 | 50.4543222 | 63.97402511 | -0.610365307 |
| homeostatic | 9dpa | 42.86591322 | 16.77739513 | 29.82165417 | -1.357385729 |
| homeostatic | 9dpa | 1535.40207 | 1456.067484 | 1495.734777 | -0.076318873 |
| homeostatic | 9dpa | 2028.423192 | 2173.611582 | 2101.017387 | 0.100134799 |
| homeostatic | 9dpa | 100.5396201 | 73.32655909 | 86.93308961 | -0.455708653 |
| homeostatic | 9dpa | 243.095859 | 284.9606433 | 264.0282511 | 0.225389615 |
| homeostatic | 9dpa | 86.22023335 | 56.57453065 | 71.397382 | -0.607279877 |
| homeostatic | 9dpa | 64.57238438 | 107.0553999 | 85.81389212 | 0.726582805 |
| homeostatic | 9dpa | 6.536835524 | 36.05522314 | 21.29602933 | 2.464184117 |
| homeostatic | 9dpa | 45.88911103 | 33.49239392 | 39.69075247 | -0.460688617 |
| homeostatic | 9dpa | 29.07219114 | 39.709915 | 34.39105307 | 0.443499937 |
| homeostatic | 9dpa | 80.6218427 | 132.426507 | 106.5241749 | 0.7159335 |
| homeostatic | 9dpa | 566.211946 | 181.3153976 | 373.7636718 | -1.642480643 |
| homeostatic | 9dpa | 118.4272863 | 63.9046298 | 91.16595803 | -0.890972297 |
| homeostatic | 9dpa | 135.0660552 | 107.3094256 | 121.1877404 | -0.332513729 |
| homeostatic | 9dpa | 125.0269263 | 152.0205586 | 138.5237425 | 0.278648006 |
| homeostatic | 9dpa | 296.1863233 | 202.6989583 | 249.4426408 | -0.548523186 |
| homeostatic | 9dpa | 147.6273325 | 59.23564757 | 103.43149 | -1.315411701 |
| homeostatic | 9dpa | 95.53110831 | 81.24561715 | 88.38836273 | -0.236293757 |
| homeostatic | 9dpa | 56.50288974 | 42.7293256 | 49.61610767 | -0.395516677 |
| homeostatic | 9dpa | 51.68113764 | 22.86018293 | 37.27066029 | -1.170112993 |
| homeostatic | 9dpa | 78.64560594 | 67.94747454 | 73.29654024 | -0.216337748 |
| homeostatic | 9dpa | 63.81016847 | 46.04988199 | 54.93002523 | -0.476263664 |
| homeostatic | 9dpa | 169.428933 | 212.9053153 | 191.1671241 | 0.333226607 |
| homeostatic | 9dpa | 101.104743 | 145.7955584 | 123.4501507 | 0.525666161 |
| homeostatic | 9dpa | 63.37797741 | 79.34752741 | 71.36275241 | 0.335516837 |
| homeostatic | 9dpa | 370.878333 | 447.7561832 | 409.3172581 | 0.272252901 |
| homeostatic | 9dpa | 4.676962432 | 38.84498211 | 21.76097227 | 3.055061549 |
| homeostatic | 9dpa | 38.21675118 | 62.61544552 | 50.41609835 | 0.71065241 |
| homeostatic | 9dpa | 266.0106928 | 298.7864825 | 282.3985876 | 0.172624445 |
| homeostatic | 9dpa | 70.85181025 | 132.5742123 | 101.7130113 | 0.904221606 |
| homeostatic | 9dpa | 3424.965414 | 3974.329678 | 3699.647546 | 0.214867104 |
| homeostatic | 9dpa | 928.0038455 | 997.6576679 | 962.8307567 | 0.105689813 |

| | | | | | |
|---|---|---|---|---|---|
| homeostatic | 9dpa | 4920.081445 | 4414.979896 | 4667.530671 | -0.156645368 |
| homeostatic | 9dpa | 43.45620542 | 23.89467468 | 33.67544005 | -0.859313333 |
| homeostatic | 9dpa | 127.0699252 | 69.54552299 | 98.30772409 | -0.873578725 |
| homeostatic | 9dpa | 122.4980261 | 193.488961 | 157.9934936 | 0.659444431 |
| homeostatic | 9dpa | 103.9585658 | 61.44829412 | 82.70342998 | -0.763414842 |
| homeostatic | 9dpa | 72.88868415 | 95.90817571 | 84.39842993 | 0.393861963 |
| homeostatic | 9dpa | 28.75436909 | 38.23222815 | 33.49329862 | 0.398145009 |
| homeostatic | 9dpa | 341.0947055 | 253.4569292 | 297.2758173 | -0.431218639 |
| homeostatic | 9dpa | 42.62361042 | 26.25666707 | 34.44013875 | -0.69404593 |
| homeostatic | 9dpa | 26.2879467 | 70.63169871 | 48.4598227 | 1.42806684 |
| homeostatic | 9dpa | 44.27287466 | 36.50029788 | 40.38658627 | -0.280380806 |
| homeostatic | 9dpa | 985.5877906 | 1153.734427 | 1069.661109 | 0.227168666 |
| homeostatic | 9dpa | 41.18860166 | 30.85379352 | 36.02119759 | -0.422344809 |
| homeostatic | 9dpa | 23.1747755 | 10.56197678 | 16.86837614 | -1.130757574 |
| homeostatic | 9dpa | 26.30615753 | 100.0289368 | 63.16754718 | 1.925817683 |
| homeostatic | 9dpa | 141.4159876 | 169.1428489 | 155.2794183 | 0.264795504 |
| homeostatic | 9dpa | 54.70218908 | 29.79858557 | 42.25038732 | -0.883043405 |
| homeostatic | 9dpa | 1753.246013 | 1532.53507 | 1642.890542 | -0.193760823 |
| homeostatic | 9dpa | 54.30350233 | 39.74816271 | 47.02583252 | -0.451164822 |
| homeostatic | 9dpa | 49.59486457 | 37.59569206 | 43.59527831 | -0.383702232 |
| homeostatic | 9dpa | 43.26810999 | 19.8433386 | 31.55572429 | -1.118858535 |
| homeostatic | 9dpa | 247.8249591 | 226.0045526 | 236.9147558 | -0.139289761 |
| homeostatic | 9dpa | 1438.212142 | 1617.58278 | 1527.897461 | 0.170979882 |
| homeostatic | 9dpa | 425.4839807 | 374.7813985 | 400.1326896 | -0.183179071 |
| homeostatic | 9dpa | 123.1411937 | 61.13017526 | 92.1356845 | -1.009878224 |
| homeostatic | 9dpa | 1140.870902 | 1383.210572 | 1262.040737 | 0.277677552 |
| homeostatic | 9dpa | 96.10002693 | 56.85024879 | 76.47513786 | -0.759291692 |
| homeostatic | 9dpa | 175.0998064 | 152.8475033 | 163.9736549 | -0.202230702 |
| homeostatic | 9dpa | 419.8143302 | 527.1487746 | 473.4815524 | 0.328988072 |
| homeostatic | 9dpa | 763.7995757 | 720.5603324 | 742.1799541 | -0.08421893 |
| homeostatic | 9dpa | 32.7233224 | 41.65924449 | 37.19128344 | 0.335381396 |
| homeostatic | 9dpa | 362.8730561 | 496.7251394 | 429.7990978 | 0.453868224 |
| homeostatic | 9dpa | 33.51050859 | 57.61111624 | 45.56081241 | 0.774640632 |
| homeostatic | 9dpa | 1943.569754 | 1661.179521 | 1802.374638 | -0.227353457 |
| homeostatic | 9dpa | 292.2339434 | 210.6756634 | 251.4548034 | -0.470687066 |
| homeostatic | 9dpa | 14.14466895 | 34.15229879 | 24.14848387 | 1.272001217 |
| homeostatic | 9dpa | 52.22639907 | 41.67326692 | 46.94983299 | -0.3309479 |
| homeostatic | 9dpa | 41.83214726 | 4.961070427 | 23.39660884 | -3.075150816 |
| homeostatic | 9dpa | 35.25634311 | 20.66545773 | 27.96090042 | -0.750747896 |
| homeostatic | 9dpa | 184.0948606 | 142.7911462 | 163.4430034 | -0.369326329 |
| homeostatic | 9dpa | 420.7036722 | 481.2194442 | 450.9615582 | 0.192467088 |
| homeostatic | 9dpa | 52.70522318 | 13.3878789 | 33.04655104 | -1.977272999 |
| homeostatic | 9dpa | 72.15201288 | 19.79735415 | 45.97468352 | -1.864033391 |
| homeostatic | 9dpa | 489.4079106 | 439.0905747 | 464.2492427 | -0.161525566 |
| homeostatic | 9dpa | 6372.186083 | 10767.86254 | 8570.024312 | 0.75684897 |

| | | | | | |
|---|---|---|---|---|---|
| homeostatic | 9dpa | 119.1543191 | 87.49959197 | 103.3269555 | -0.445830556 |
| homeostatic | 9dpa | 378.8224199 | 462.2600969 | 420.5412584 | 0.285227812 |
| homeostatic | 9dpa | 59.86373849 | 48.78540347 | 54.32457098 | -0.28673486 |
| homeostatic | 9dpa | 27.39364633 | 7.840807456 | 17.61722689 | -1.80688622 |
| homeostatic | 9dpa | 62.257413 | 25.89444545 | 44.07592922 | -1.2609462 |
| homeostatic | 9dpa | 146.9333311 | 101.1101721 | 124.0217516 | -0.537139332 |
| homeostatic | 9dpa | 648.634691 | 926.5994078 | 787.6170494 | 0.51524232 |
| homeostatic | 9dpa | 76.09568359 | 102.8726021 | 89.48414282 | 0.435053458 |
| homeostatic | 9dpa | 15.6063055 | 62.93530053 | 39.27080302 | 2.012925464 |
| homeostatic | 9dpa | 111.8840529 | 65.9044494 | 88.89425116 | -0.765413955 |
| homeostatic | 9dpa | 146.29399 | 196.3748491 | 171.3344195 | 0.423318138 |
| homeostatic | 9dpa | 45.36076219 | 37.42197326 | 41.39136773 | -0.278250607 |
| homeostatic | 9dpa | 1341.018407 | 1536.765349 | 1438.891878 | 0.197357514 |
| homeostatic | 9dpa | 136.5768958 | 120.0783562 | 128.327626 | -0.194621797 |
| homeostatic | 9dpa | 20.37254209 | 31.72945745 | 26.05099977 | 0.635567154 |
| homeostatic | 9dpa | 2170.534384 | 2439.370722 | 2304.952553 | 0.169226192 |
| homeostatic | 9dpa | 40.2461989 | 16.33241418 | 28.28930654 | -1.291858035 |
| homeostatic | 9dpa | 13053.71593 | 12086.57762 | 12570.14678 | -0.111208149 |
| homeostatic | 9dpa | 17.6299508 | 1.001799549 | 9.315875175 | -4.099639533 |
| homeostatic | 9dpa | 94.57947188 | 65.92395448 | 80.25171318 | -0.512104444 |
| homeostatic | 9dpa | 166.9663752 | 113.9083169 | 140.437346 | -0.547562113 |
| homeostatic | 9dpa | 1479.600486 | 1676.15587 | 1577.878178 | 0.180671471 |
| homeostatic | 9dpa | 56.01590559 | 100.5245567 | 78.27023115 | 0.848448386 |
| homeostatic | 9dpa | 19.39497227 | 39.2440717 | 29.31952198 | 1.011178711 |
| homeostatic | 9dpa | 738.4364011 | 653.1828771 | 695.8096391 | -0.173486312 |
| homeostatic | 9dpa | 188.7940037 | 161.6550268 | 175.2245153 | -0.220392859 |
| homeostatic | 9dpa | 34.68997708 | 52.56258454 | 43.62628081 | 0.593046461 |
| homeostatic | 9dpa | 604.0352583 | 543.1321018 | 573.5836801 | -0.155047528 |
| homeostatic | 9dpa | 342.1615718 | 279.8823941 | 311.0219829 | -0.291613288 |
| homeostatic | 9dpa | 163.1074786 | 61.82390089 | 112.4656897 | -1.399405291 |
| homeostatic | 9dpa | 110.3632182 | 40.79615634 | 75.57968728 | -1.437779874 |
| homeostatic | 9dpa | 8.834262371 | 72.86562732 | 40.84994484 | 3.043921855 |
| homeostatic | 9dpa | 33.62596421 | 131.9538399 | 82.78990206 | 1.97288491 |
| homeostatic | 9dpa | 47.13985177 | 57.85802507 | 52.49893842 | 0.293899461 |
| homeostatic | 9dpa | 32.21186078 | 41.31968296 | 36.76577187 | 0.355515863 |
| homeostatic | 9dpa | 365.3305467 | 237.6572009 | 301.4938738 | -0.622651144 |
| homeostatic | 9dpa | 61.38594664 | 129.0577618 | 95.22185419 | 1.072913832 |
| homeostatic | 9dpa | 27.58383185 | 40.74296475 | 34.1633983 | 0.568568502 |
| homeostatic | 9dpa | 242.6480267 | 284.9879783 | 263.8180025 | 0.232292225 |
| homeostatic | 9dpa | 26.72919464 | 12.78595047 | 19.75757256 | -1.063621411 |
| homeostatic | 9dpa | 258.5884264 | 297.4995989 | 278.0440127 | 0.199807805 |
| homeostatic | 9dpa | 55.70575021 | 36.13029045 | 45.91802033 | -0.636789212 |
| homeostatic | 9dpa | 7143.321014 | 6559.252174 | 6851.286594 | -0.123039933 |
| homeostatic | 9dpa | 28.49394583 | 39.62893828 | 34.06144205 | 0.485874972 |
| homeostatic | 9dpa | 64.07501996 | 81.60225059 | 72.83863528 | 0.342565567 |

| | | | | | |
|---|---|---|---|---|---|
| homeostatic | 9dpa | 58.604172 | 49.41278742 | 54.00847971 | -0.254054773 |
| homeostatic | 9dpa | 30.87078505 | 41.79631132 | 36.33354819 | 0.439641775 |
| homeostatic | 9dpa | 461.6354789 | 517.484378 | 489.5599284 | 0.164717982 |
| homeostatic | 9dpa | 158.1492806 | 126.6179114 | 142.383596 | -0.324939541 |
| homeostatic | 9dpa | 35.62976079 | 21.48679858 | 28.55827968 | -0.744818559 |
| homeostatic | 9dpa | 15.84685824 | 27.33356505 | 21.59021164 | 0.778258562 |
| homeostatic | 9dpa | 221.6311774 | 189.9396579 | 205.7854176 | -0.223171437 |
| homeostatic | 9dpa | 65.86924476 | 84.92974336 | 75.39949406 | 0.357569379 |
| homeostatic | 9dpa | 12.12247974 | 42.8480139 | 27.48524682 | 1.816051227 |
| homeostatic | 9dpa | 200.2039567 | 231.2792064 | 215.7415815 | 0.203092576 |
| homeostatic | 9dpa | 33.28601289 | 78.80874574 | 56.04737932 | 1.242127247 |
| homeostatic | 9dpa | 1296.53692 | 1463.899184 | 1380.218052 | 0.17695539 |
| homeostatic | 9dpa | 35.39578056 | 48.70166273 | 42.04872164 | 0.454862713 |
| homeostatic | 9dpa | 86.35105758 | 68.59293842 | 77.471998 | -0.346215231 |
| homeostatic | 9dpa | 70.11371646 | 114.3560973 | 92.23490686 | 0.702113817 |
| homeostatic | 9dpa | 160.2182994 | 212.6564783 | 186.4373889 | 0.409258823 |
| homeostatic | 9dpa | 239.1730709 | 404.8648201 | 322.0189455 | 0.758275626 |
| homeostatic | 9dpa | 130.9895642 | 15.48235004 | 73.23595712 | -3.081675181 |
| homeostatic | 9dpa | 53.75461161 | 44.13540839 | 48.94501 | -0.280481208 |
| homeostatic | 9dpa | 336.9039539 | 220.5459615 | 278.7249577 | -0.610596184 |
| homeostatic | 9dpa | 19.53614222 | 35.29725381 | 27.41669801 | 0.857843929 |
| homeostatic | 9dpa | 89.05483873 | 16.16315798 | 52.60899835 | -2.460215671 |
| homeostatic | 9dpa | 67.44682335 | 17.47772398 | 42.46227366 | -1.945545692 |
| homeostatic | 9dpa | 29.15835836 | 42.22131729 | 35.68983783 | 0.537794029 |
| homeostatic | 9dpa | 13.5112248 | 112.5169029 | 63.01406387 | 3.0576823 |
| homeostatic | 9dpa | 27.0221897 | 12.46458471 | 19.7433872 | -1.11182017 |
| homeostatic | 9dpa | 2599.074029 | 3243.430493 | 2921.252261 | 0.319843991 |
| homeostatic | 9dpa | 60.52525268 | 47.45458686 | 53.98991977 | -0.363270779 |
| homeostatic | 9dpa | 519.1107109 | 348.044479 | 433.5775949 | -0.577576989 |
| homeostatic | 9dpa | 210.0111989 | 678.3814931 | 444.196346 | 1.69180994 |
| homeostatic | 9dpa | 59.92322212 | 88.53902096 | 74.23112154 | 0.559717978 |
| homeostatic | 9dpa | 20.72909504 | 41.77645784 | 31.25277644 | 1.019134791 |
| homeostatic | 9dpa | 172.9556318 | 69.12892773 | 121.0422798 | -1.321415552 |
| homeostatic | 9dpa | 66.91905882 | 44.11049294 | 55.51477588 | -0.591056356 |
| homeostatic | 9dpa | 414.9626981 | 348.5504024 | 381.7565502 | -0.25180652 |
| homeostatic | 9dpa | 32.33417947 | 21.69084136 | 27.01251041 | -0.571136465 |
| homeostatic | 9dpa | 47.74111651 | 38.02591347 | 42.88351499 | -0.343403991 |
| homeostatic | 9dpa | 122.8502342 | 190.134618 | 156.4924261 | 0.627757673 |
| homeostatic | 9dpa | 362.9882385 | 232.3727304 | 297.6804844 | -0.64173387 |
| homeostatic | 9dpa | 48.93587495 | 73.27733222 | 61.10660359 | 0.580909559 |
| homeostatic | 9dpa | 243.6495225 | 163.4513039 | 203.5504132 | -0.573600477 |
| homeostatic | 9dpa | 96.80719824 | 72.91613856 | 84.8616684 | -0.41546502 |
| homeostatic | 9dpa | 6630.046142 | 7475.264545 | 7052.655344 | 0.173022964 |
| homeostatic | 9dpa | 121.2631395 | 90.75518236 | 106.0091609 | -0.422209518 |
| homeostatic | 9dpa | 7071.63909 | 6802.487757 | 6937.063424 | -0.05602554 |

| | | | | | |
|---|---|---|---|---|---|
| homeostatic | 9dpa | 880.6425247 | 1014.878762 | 947.7606434 | 0.203411669 |
| homeostatic | 9dpa | 45.33564326 | 182.6794228 | 114.007533 | 2.011318081 |
| homeostatic | 9dpa | 66.67112677 | 25.55580973 | 46.11346825 | -1.381676413 |
| homeostatic | 9dpa | 70.84160713 | 8.50469216 | 39.67314964 | -3.05803166 |
| homeostatic | 9dpa | 140.9122752 | 155.6195595 | 148.2659174 | 0.151573978 |
| homeostatic | 9dpa | 46.54745434 | 35.71362495 | 41.13053964 | -0.401017314 |
| homeostatic | 9dpa | 436.039023 | 397.582294 | 416.8106585 | -0.129686592 |
| homeostatic | 9dpa | 208.779551 | 52.51583701 | 130.647694 | -1.989325298 |
| homeostatic | 9dpa | 24.21052998 | 2.838432056 | 13.52448102 | -3.068192861 |
| homeostatic | 9dpa | 79.40411435 | 57.20404663 | 68.30408049 | -0.482736935 |
| homeostatic | 9dpa | 2723.461916 | 3324.4819 | 3023.971908 | 0.287836703 |
| homeostatic | 9dpa | 30.97159139 | 5.937987769 | 18.45478958 | -2.371552287 |
| homeostatic | 9dpa | 176.8265754 | 159.9448824 | 168.3857289 | -0.143996323 |
| homeostatic | 9dpa | 353.8689013 | 387.8616148 | 370.865258 | 0.136711003 |
| homeostatic | 9dpa | 131.1868294 | 166.0128512 | 148.5998403 | 0.338266492 |
| homeostatic | 9dpa | 166.9335512 | 112.1594352 | 139.5464932 | -0.572747748 |
| homeostatic | 9dpa | 48.19937725 | 6.010797295 | 27.10508727 | -2.99114118 |
| homeostatic | 9dpa | 449.2786755 | 682.6764144 | 565.977545 | 0.604234806 |
| homeostatic | 9dpa | 38.90397545 | 27.68673114 | 33.2953533 | -0.494422312 |
| homeostatic | 9dpa | 8278.692801 | 9823.837711 | 9051.265256 | 0.246909339 |
| homeostatic | 9dpa | 22.82843668 | 43.4786338 | 33.15353524 | 0.931593946 |
| homeostatic | 9dpa | 29.72901866 | 45.62190718 | 37.67546292 | 0.607755266 |
| homeostatic | 9dpa | 54.42686171 | 39.92318105 | 47.17502138 | -0.45547202 |
| homeostatic | 9dpa | 50.20695213 | 37.19121943 | 43.69908578 | -0.437701149 |
| homeostatic | 9dpa | 81.51048725 | 227.1964673 | 154.3534773 | 1.477954181 |
| homeostatic | 9dpa | 105.2853682 | 45.7462343 | 75.51580127 | -1.206446177 |
| homeostatic | 9dpa | 38.62537508 | 106.8088734 | 72.71712425 | 1.466105341 |
| homeostatic | 9dpa | 38.62537508 | 106.8088734 | 72.71712425 | 1.466105341 |
| homeostatic | 9dpa | 86.47014234 | 136.4080746 | 111.4391085 | 0.660076675 |
| homeostatic | 9dpa | 191.1251987 | 209.3077835 | 200.2164911 | 0.123197462 |
| homeostatic | 9dpa | 42.84171038 | 30.72733241 | 36.7845214 | -0.474148129 |
| homeostatic | 9dpa | 114.8384094 | 72.11043106 | 93.47442023 | -0.672061086 |
| homeostatic | 9dpa | 66.85523935 | 54.05201297 | 60.45362616 | -0.322085955 |
| homeostatic | 9dpa | 213.7369111 | 118.9646217 | 166.3507664 | -0.843767474 |
| homeostatic | 9dpa | 86.61446409 | 73.54766867 | 80.08106638 | -0.239774947 |
| homeostatic | 9dpa | 6122.257625 | 6570.355006 | 6346.306316 | 0.101661373 |
| homeostatic | 9dpa | 84.2020159 | 136.5698843 | 110.3859501 | 0.698773349 |
| homeostatic | 9dpa | 50.48835662 | 24.43613413 | 37.46224537 | -1.051821485 |
| homeostatic | 9dpa | 288.8230546 | 325.3803576 | 307.1017061 | 0.17320124 |
| homeostatic | 9dpa | 101.9717483 | 199.28557 | 150.6286592 | 0.964945768 |
| homeostatic | 9dpa | 138.9406288 | 164.8448907 | 151.8927598 | 0.237470548 |
| homeostatic | 9dpa | 221.1160644 | 89.50345182 | 155.3097581 | -1.304008868 |
| homeostatic | 9dpa | 29.73954777 | 16.21420399 | 22.97687588 | -0.870365069 |
| homeostatic | 9dpa | 49.48089435 | 140.4711024 | 94.97599838 | 1.502914569 |
| homeostatic | 9dpa | 132.4892916 | 50.85538962 | 91.67234062 | -1.381246395 |

| | | | | | |
|---|---|---|---|---|---|
| homeostatic | 9dpa | 38.72050563 | 56.99676395 | 47.85863479 | 0.552212984 |
| homeostatic | 9dpa | 74.18412676 | 55.53728506 | 64.86070591 | -0.431293234 |
| homeostatic | 9dpa | 123.0526461 | 147.3793719 | 135.216009 | 0.255784964 |
| homeostatic | 9dpa | 65.47613219 | 51.18042826 | 58.32828022 | -0.367143703 |
| homeostatic | 9dpa | 84.15946884 | 18.42710149 | 51.29328517 | -2.193967406 |
| homeostatic | 9dpa | 554.9118172 | 812.8108029 | 683.86131 | 0.550014101 |
| homeostatic | 9dpa | 869.5624027 | 1050.237212 | 959.8998072 | 0.271512405 |
| homeostatic | 9dpa | 41.35132882 | 27.75562831 | 34.55347857 | -0.577659637 |
| homeostatic | 9dpa | 325.5579738 | 298.4624817 | 312.0102277 | -0.121474126 |
| homeostatic | 9dpa | 184.2626064 | 136.8515081 | 160.5570573 | -0.429674772 |
| homeostatic | 9dpa | 30.83297268 | 53.46979404 | 42.15138336 | 0.794347343 |
| homeostatic | 9dpa | 123.8156843 | 34.34549296 | 79.08058864 | -1.8469133 |
| homeostatic | 9dpa | 1553.216335 | 1647.21845 | 1600.217393 | 0.086574664 |
| homeostatic | 9dpa | 28.87755291 | 3.506298422 | 16.19192567 | -3.022036191 |
| homeostatic | 9dpa | 117.8286378 | 309.3406077 | 213.5846227 | 1.392836579 |
| homeostatic | 9dpa | 53.46534129 | 89.28786529 | 71.37660329 | 0.742743247 |
| homeostatic | 9dpa | 900.2783141 | 1022.051296 | 961.1648048 | 0.182992183 |
| homeostatic | 9dpa | 13290.28341 | 14536.07345 | 13913.17843 | 0.129464124 |
| homeostatic | 9dpa | 130.8115474 | 99.50585883 | 115.1587031 | -0.400653139 |
| homeostatic | 9dpa | 77.66966342 | 126.1048348 | 101.8872491 | 0.698134533 |
| homeostatic | 9dpa | 208.0245024 | 186.7878009 | 197.4061517 | -0.153262144 |
| homeostatic | 9dpa | 114.6533351 | 29.29119553 | 71.97226534 | -1.971771888 |
| homeostatic | 9dpa | 168.8977085 | 38.65837127 | 103.7780399 | -2.125147887 |
| homeostatic | 9dpa | 11.16263689 | 39.9858116 | 25.57422425 | 1.84092816 |
| homeostatic | 9dpa | 87.89666853 | 131.1823725 | 109.5395205 | 0.580536178 |
| homeostatic | 9dpa | 243.0195909 | 313.4284183 | 278.2240046 | 0.369285342 |
| homeostatic | 9dpa | 85.45898089 | 72.31120505 | 78.88509297 | -0.25150898 |
| homeostatic | 9dpa | 186.8321813 | 32.99517222 | 109.9136767 | -2.502073405 |
| homeostatic | 9dpa | 46.91738705 | 13.18329139 | 30.05033922 | -1.82272621 |
| homeostatic | 9dpa | 712.308884 | 651.7696076 | 682.0392458 | -0.130261945 |
| homeostatic | 9dpa | 362.1272543 | 283.7533606 | 322.9403075 | -0.350958665 |
| homeostatic | 9dpa | 528.7473627 | 684.0155426 | 606.3814526 | 0.369897678 |
| homeostatic | 9dpa | 14458.20508 | 11930.35971 | 13194.28239 | -0.277259149 |
| homeostatic | 9dpa | 385.5108941 | 646.6895216 | 516.1002079 | 0.746732438 |
| homeostatic | 9dpa | 178.2741966 | 230.701098 | 204.4876473 | 0.374136448 |
| homeostatic | 9dpa | 44.28467517 | 22.80414472 | 33.54440995 | -0.964211582 |
| homeostatic | 9dpa | 123.3203918 | 170.7035039 | 147.0119479 | 0.470522669 |
| homeostatic | 9dpa | 208.0528802 | 244.9260689 | 226.4894746 | 0.235198519 |
| homeostatic | 9dpa | 106.9689345 | 77.51546349 | 92.242199 | -0.468583755 |
| homeostatic | 9dpa | 6.088477721 | 49.38259077 | 27.73553424 | 3.013570181 |
| homeostatic | 9dpa | 50.26808708 | 64.22413633 | 57.24611171 | 0.346784184 |
| homeostatic | 9dpa | 182.9853662 | 48.30508599 | 115.6452261 | -1.920273392 |
| homeostatic | 9dpa | 347.6043336 | 253.4583345 | 300.5313341 | -0.455999537 |
| homeostatic | 9dpa | 15.59166686 | 51.05306451 | 33.32236569 | 1.708889139 |
| homeostatic | 9dpa | 25.91174341 | 14.3431081 | 20.12742575 | -0.850808791 |

| | | | | | |
|---|---|---|---|---|---|
| homeostatic | 9dpa | 67.49276825 | 35.79950762 | 51.64613793 | -0.917219996 |
| homeostatic | 9dpa | 103.8906786 | 77.3666007 | 90.62863967 | -0.42351752 |
| homeostatic | 9dpa | 16471.16577 | 18524.86905 | 17498.01741 | 0.169463685 |
| homeostatic | 9dpa | 164.4826644 | 148.741207 | 156.6119357 | -0.147412283 |
| homeostatic | 9dpa | 33.82112994 | 42.75514267 | 38.28813631 | 0.348775812 |
| homeostatic | 9dpa | 2886.981023 | 2353.181656 | 2620.08134 | -0.294821204 |
| homeostatic | 9dpa | 68.33343614 | 87.24486196 | 77.78914905 | 0.353740672 |
| homeostatic | 9dpa | 574.7389409 | 643.9403314 | 609.3396362 | 0.167379246 |
| homeostatic | 9dpa | 94.50303365 | 24.2979881 | 59.40051088 | -1.956836206 |
| homeostatic | 9dpa | 211.7038306 | 185.7625367 | 198.7331837 | -0.184743961 |
| homeostatic | 9dpa | 717.5392918 | 856.1150511 | 786.8271715 | 0.255618151 |
| homeostatic | 9dpa | 331.4440075 | 190.9535405 | 261.198774 | -0.79652624 |
| homeostatic | 9dpa | 116.6786475 | 85.36895532 | 101.0238014 | -0.442344075 |
| homeostatic | 9dpa | 124.0764802 | 36.13773282 | 80.10710653 | -1.776834165 |
| homeostatic | 9dpa | 560.5837618 | 498.9864725 | 529.7851172 | -0.164210912 |
| homeostatic | 9dpa | 10.3680333 | 29.74323241 | 20.05563285 | 1.520809549 |
| homeostatic | 9dpa | 237.0098293 | 126.0577503 | 181.5337898 | -0.908321367 |
| homeostatic | 9dpa | 17.02898589 | 65.26208939 | 41.14553764 | 1.935919839 |
| homeostatic | 9dpa | 11.61359803 | 37.56671629 | 24.59015716 | 1.689690509 |
| homeostatic | 9dpa | 118.0324736 | 65.04459942 | 91.53853649 | -0.85518227 |
| homeostatic | 9dpa | 154.4929512 | 181.7473746 | 168.1201629 | 0.231717482 |
| homeostatic | 9dpa | 316.7533132 | 287.2579186 | 302.0056159 | -0.136540939 |
| homeostatic | 9dpa | 2090.581542 | 2464.625292 | 2277.603417 | 0.238243591 |
| homeostatic | 9dpa | 50.89766702 | 13.41696146 | 32.15731424 | -1.925214279 |
| homeostatic | 9dpa | 36.76077611 | 29.70640886 | 33.23359249 | -0.323266436 |
| homeostatic | 9dpa | 46.76309979 | 27.52756706 | 37.14533343 | -0.75984915 |
| homeostatic | 9dpa | 58.12257428 | 142.9579537 | 100.540264 | 1.298018024 |
| homeostatic | 9dpa | 129.0342109 | 146.1241035 | 137.5791572 | 0.176877694 |
| homeostatic | 9dpa | 72.82783308 | 26.04012946 | 49.43398127 | -1.483528284 |
| homeostatic | 9dpa | 21.60058031 | 30.03588339 | 25.81823185 | 0.468761863 |
| homeostatic | 9dpa | 178.6460533 | 32.60131995 | 105.6236866 | -2.45386038 |
| homeostatic | 9dpa | 2.01485152 | 19.89096279 | 10.95290716 | 3.30085986 |
| homeostatic | 9dpa | 445.1728939 | 394.9842539 | 420.0785739 | -0.173051167 |
| homeostatic | 9dpa | 84.28187695 | 60.66442409 | 72.47315052 | -0.466202371 |
| homeostatic | 9dpa | 1530.109638 | 1402.945825 | 1466.527731 | -0.127408176 |
| homeostatic | 9dpa | 24.55543854 | 37.7554378 | 31.15543817 | 0.611517756 |
| homeostatic | 9dpa | 65.87436455 | 96.58833308 | 81.23134881 | 0.550856071 |
| homeostatic | 9dpa | 435.7858644 | 363.6576454 | 399.7217549 | -0.263835956 |
| homeostatic | 9dpa | 84.42049342 | 10.4061697 | 47.41333156 | -3.021429196 |
| homeostatic | 9dpa | 165.9670529 | 233.6158768 | 199.7914649 | 0.491590054 |
| homeostatic | 9dpa | 562.4502435 | 665.2910631 | 613.8706533 | 0.241326514 |
| homeostatic | 9dpa | 285.6064723 | 477.6181303 | 381.6123013 | 0.740749256 |
| homeostatic | 9dpa | 179.254148 | 146.4278488 | 162.8409984 | -0.300213554 |
| homeostatic | 9dpa | 1384.226079 | 1531.072933 | 1457.649506 | 0.144719923 |
| homeostatic | 9dpa | 84.80225357 | 48.27846442 | 66.54035899 | -0.805801491 |

| | | | | | |
| --- | --- | --- | --- | --- | --- |
| homeostatic | 9dpa | 105.2410833 | 46.46526819 | 75.85317574 | -1.183735172 |
| homeostatic | 9dpa | 2141.513954 | 1978.671022 | 2060.092488 | -0.115442064 |
| homeostatic | 9dpa | 72.04718721 | 104.4043654 | 88.22577631 | 0.538178867 |
| homeostatic | 9dpa | 67.0714368 | 47.78696785 | 57.42920232 | -0.494858705 |
| homeostatic | 9dpa | 173.9298666 | 63.93452138 | 118.932194 | -1.445028217 |
| homeostatic | 9dpa | 7.794937386 | 61.8858434 | 34.84039039 | 2.98889971 |
| homeostatic | 9dpa | 414.4908026 | 551.0298086 | 482.7603056 | 0.409531722 |
| homeostatic | 9dpa | 33.76022549 | 70.25060358 | 52.00541454 | 1.056675454 |
| homeostatic | 9dpa | 35.17475197 | 294.0565211 | 164.6156365 | 3.063094208 |
| homeostatic | 9dpa | 27924.83578 | 32377.09422 | 30150.965 | 0.213399565 |
| homeostatic | 9dpa | 32.1949134 | 72.49937855 | 52.34714597 | 1.16904457 |
| homeostatic | 9dpa | 90.10246196 | 76.18605732 | 83.14425964 | -0.237626258 |
| homeostatic | 9dpa | 36.59738404 | 63.70506385 | 50.15122394 | 0.794093233 |
| homeostatic | 9dpa | 16.52145236 | 37.36760521 | 26.94452879 | 1.171972805 |
| homeostatic | 9dpa | 52.47819422 | 66.32399082 | 59.40109252 | 0.341449101 |
| homeostatic | 9dpa | 5676.589033 | 6102.334653 | 5889.461843 | 0.104691662 |
| homeostatic | 9dpa | 903.2754109 | 728.0647601 | 815.6700855 | -0.310858966 |
| homeostatic | 9dpa | 280.7192167 | 346.42371 | 313.5714633 | 0.306277061 |
| homeostatic | 9dpa | 45.37871112 | 22.38681794 | 33.88276453 | -1.020164504 |
| homeostatic | 9dpa | 39.63698207 | 107.6313985 | 73.63419027 | 1.438895259 |
| homeostatic | 9dpa | 159.2651375 | 114.7830029 | 137.0240702 | -0.469639823 |
| homeostatic | 9dpa | 2025.528134 | 1690.614663 | 1858.071398 | -0.260704756 |
| homeostatic | 9dpa | 148.5871215 | 191.2379815 | 169.9125515 | 0.358806817 |
| homeostatic | 9dpa | 72.76103427 | 21.06804451 | 46.91453939 | -1.782139611 |
| homeostatic | 9dpa | 15.82740296 | 52.55605962 | 34.19173129 | 1.735067507 |
| homeostatic | 9dpa | 1783.509501 | 1461.721751 | 1622.615626 | -0.287032199 |
| homeostatic | 9dpa | 99.75523781 | 26.40236109 | 63.07879945 | -1.917551949 |
| homeostatic | 9dpa | 3478.19109 | 3824.986975 | 3651.589033 | 0.137939609 |
| homeostatic | 9dpa | 198.6539256 | 277.2715544 | 237.96274 | 0.47947406 |
| homeostatic | 9dpa | 257.291322 | 183.3857301 | 220.3385261 | -0.489633213 |
| homeostatic | 9dpa | 94.82537999 | 33.46706402 | 64.14622201 | -1.505013281 |
| homeostatic | 9dpa | 117.0996841 | 31.81098977 | 74.45533695 | -1.875583127 |
| homeostatic | 9dpa | 119.7101943 | 20.62588459 | 70.16803943 | -2.538401179 |
| homeostatic | 9dpa | 2242.986853 | 2011.808494 | 2127.397674 | -0.156934918 |
| homeostatic | 9dpa | 37.81077291 | 19.60126681 | 28.70601986 | -0.955194838 |
| homeostatic | 9dpa | 215.9972134 | 140.8079743 | 178.4025938 | -0.61442703 |
| homeostatic | 9dpa | 40.48294813 | 21.70563485 | 31.09429149 | -0.895536773 |
| homeostatic | 9dpa | 39.65441539 | 10.90045265 | 25.27743402 | -1.855952768 |
| homeostatic | 9dpa | 126.8716447 | 142.4655148 | 134.6685797 | 0.163894172 |
| homeostatic | 9dpa | 19.22204974 | 63.89610421 | 41.55907698 | 1.73002271 |
| homeostatic | 9dpa | 27.64229145 | 20.92205313 | 24.28217229 | -0.410509772 |
| homeostatic | 9dpa | 22.66417313 | 47.90884061 | 35.28650687 | 1.079758778 |
| homeostatic | 9dpa | 265.000248 | 202.7719335 | 233.8860907 | -0.387039318 |
| homeostatic | 9dpa | 15.33004353 | 127.3028924 | 71.31646797 | 3.053774504 |
| homeostatic | 9dpa | 295.3680558 | 438.9520706 | 367.1600632 | 0.57176799 |

| | | | | | |
|---|---|---|---|---|---|
| homeostatic | 9dpa | 1239.297845 | 1180.348348 | 1209.823097 | -0.070337575 |
| homeostatic | 9dpa | 7.847607942 | 25.89692375 | 16.87226584 | 1.728252849 |
| homeostatic | 9dpa | 104.1666744 | 136.8012275 | 120.483951 | 0.388457678 |
| homeostatic | 9dpa | 30.26419918 | 21.76535994 | 26.01477956 | -0.49569792 |
| homeostatic | 9dpa | 346.3901383 | 288.1382839 | 317.2642111 | -0.261906515 |
| homeostatic | 9dpa | 51.84347678 | 23.39209909 | 37.61778793 | -1.148327028 |
| homeostatic | 9dpa | 1121.77781 | 1217.401593 | 1169.589702 | 0.11845138 |
| homeostatic | 9dpa | 1582.263597 | 1990.390163 | 1786.32688 | 0.331590335 |
| homeostatic | 9dpa | 32.30046085 | 23.09232869 | 27.69639477 | -0.489528767 |
| homeostatic | 9dpa | 75.87264882 | 28.61326933 | 52.24295907 | -1.403876469 |
| homeostatic | 9dpa | 394.1372641 | 316.8516317 | 355.4944479 | -0.31214072 |
| homeostatic | 9dpa | 63.16952635 | 93.81860115 | 78.49406375 | 0.571612624 |
| homeostatic | 9dpa | 59.3178654 | 29.1836236 | 44.2507445 | -1.023766361 |
| homeostatic | 9dpa | 121.3408614 | 97.33107295 | 109.3359672 | -0.311227566 |
| homeostatic | 9dpa | 2413.346068 | 2622.400316 | 2517.873192 | 0.120432974 |
| homeostatic | 9dpa | 205.406781 | 228.6399219 | 217.0233515 | 0.158540186 |
| homeostatic | 9dpa | 28.9616377 | 69.64213427 | 49.30188598 | 1.262591402 |
| homeostatic | 9dpa | 294.0825629 | 251.9540602 | 273.0183116 | -0.224746647 |
| homeostatic | 9dpa | 34.05777126 | 47.14818405 | 40.60297765 | 0.460872309 |
| homeostatic | 9dpa | 8.886932926 | 47.018591 | 27.95276196 | 2.405846363 |
| homeostatic | 9dpa | 314.8137884 | 265.9350668 | 290.3744276 | -0.246118233 |
| homeostatic | 9dpa | 1397.019668 | 1449.585495 | 1423.302582 | 0.056043635 |
| homeostatic | 9dpa | 184.8133242 | 208.1141016 | 196.4637129 | 0.171573585 |
| homeostatic | 9dpa | 82.17245252 | 104.5363553 | 93.35440392 | 0.337407491 |
| homeostatic | 9dpa | 10.82396039 | 52.46466546 | 31.64431293 | 2.27134786 |
| homeostatic | 9dpa | 4.284484322 | 34.37929108 | 19.3318877 | 2.995822534 |
| homeostatic | 9dpa | 246.5028202 | 269.5007926 | 258.0018064 | 0.120019077 |
| homeostatic | 9dpa | 49.87648593 | 67.77069777 | 58.82359185 | 0.434864681 |
| homeostatic | 9dpa | 32.89713589 | 73.47155789 | 53.18434689 | 1.157167581 |
| homeostatic | 9dpa | 73.02145229 | 95.17415382 | 84.09780306 | 0.387180192 |
| homeostatic | 9dpa | 23.86554789 | 63.2633528 | 43.56445034 | 1.408020508 |
| homeostatic | 9dpa | 1486.668111 | 1714.821096 | 1600.744604 | 0.207130999 |
| homeostatic | 9dpa | 296.2184495 | 255.9077241 | 276.0630868 | -0.211970274 |
| homeostatic | 9dpa | 132.2290092 | 204.8344841 | 168.5317466 | 0.630774833 |
| homeostatic | 9dpa | 179.9520513 | 198.7203303 | 189.3361908 | 0.139261662 |
| homeostatic | 9dpa | 194.6592591 | 258.8867255 | 226.7729923 | 0.411731569 |
| homeostatic | 9dpa | 150.5185794 | 118.7631929 | 134.6408861 | -0.340322781 |
| homeostatic | 9dpa | 56.49544655 | 67.338208 | 61.91682728 | 0.23740793 |
| homeostatic | 9dpa | 183.7351057 | 160.1422279 | 171.9386668 | -0.1943671 |
| homeostatic | 9dpa | 29.60042111 | 38.00423832 | 33.80232972 | 0.372366869 |
| homeostatic | 9dpa | 144.3913375 | 163.8126409 | 154.1019892 | 0.191796831 |
| homeostatic | 9dpa | 350.4122741 | 386.6196212 | 368.5159477 | 0.147125285 |
| homeostatic | 9dpa | 1019.224176 | 911.2737848 | 965.2489803 | -0.161282079 |
| homeostatic | 9dpa | 18.27211819 | 32.31604397 | 25.29408108 | 0.818108463 |
| homeostatic | 9dpa | 979.8922382 | 1161.998121 | 1070.94518 | 0.246046126 |

| | | | | | |
|---|---|---|---|---|---|
| homeostatic | 9dpa | 103.7248014 | 70.45090698 | 87.08785421 | -0.553906277 |
| homeostatic | 9dpa | 140.191953 | 36.88748401 | 88.5397185 | -1.926407866 |
| homeostatic | 9dpa | 30.76079779 | 18.77696855 | 24.76888317 | -0.698960617 |
| homeostatic | 9dpa | 53.50478832 | 28.35226294 | 40.92852563 | -0.911091435 |
| homeostatic | 9dpa | 28.16672332 | 3.506298422 | 15.83651087 | -2.98618296 |
| homeostatic | 9dpa | 212.5288449 | 77.40327634 | 144.9660606 | -1.458070076 |
| homeostatic | 9dpa | 61.37822615 | 25.19154538 | 43.28488577 | -1.277595736 |
| homeostatic | 9dpa | 715.834048 | 665.4903237 | 690.6621859 | -0.104028548 |
| homeostatic | 9dpa | 80.34318193 | 203.0822285 | 141.7127052 | 1.338451084 |
| homeostatic | 9dpa | 128.8424065 | 102.0258215 | 115.434114 | -0.336032906 |
| homeostatic | 9dpa | 281.8510263 | 304.1763012 | 293.0136638 | 0.108175366 |
| homeostatic | 9dpa | 73.722721 | 61.53980143 | 67.63126121 | -0.265490475 |
| homeostatic | 9dpa | 16.06789553 | 34.98741494 | 25.52765524 | 1.125839718 |
| homeostatic | 9dpa | 31.46786737 | 49.4069596 | 40.43741349 | 0.646741574 |
| homeostatic | 9dpa | 207.7488829 | 233.8026759 | 220.7757794 | 0.173928558 |
| homeostatic | 9dpa | 444.5281659 | 497.7684387 | 471.1483023 | 0.164176014 |
| homeostatic | 9dpa | 32.6196545 | 19.14055579 | 25.88010515 | -0.762678678 |
| homeostatic | 9dpa | 103.7454514 | 285.7629137 | 194.7541826 | 1.461163835 |
| homeostatic | 9dpa | 156.1731749 | 288.0619985 | 222.1175867 | 0.881675463 |
| homeostatic | 9dpa | 445.9911617 | 490.4340074 | 468.2125845 | 0.131735278 |
| homeostatic | 9dpa | 2080.777493 | 1385.056484 | 1732.916989 | -0.587258771 |
| homeostatic | 9dpa | 41.96234356 | 50.12868607 | 46.04551482 | 0.269117022 |
| homeostatic | 9dpa | 60.28881576 | 46.91846169 | 53.60363873 | -0.364892103 |
| homeostatic | 9dpa | 80.01089504 | 46.75951802 | 63.38520653 | -0.775234206 |
| homeostatic | 9dpa | 110.0833685 | 87.57820995 | 98.83078924 | -0.340057174 |
| homeostatic | 9dpa | 74.07667568 | 20.44640789 | 47.26154178 | -1.854720366 |
| homeostatic | 9dpa | 247.0404781 | 201.1436648 | 224.0920715 | -0.298571579 |
| homeostatic | 9dpa | 55.42902032 | 110.3238064 | 82.87641338 | 0.994578466 |
| homeostatic | 9dpa | 130.8776236 | 148.811723 | 139.8446733 | 0.188381347 |
| homeostatic | 9dpa | 525.5813187 | 589.9832385 | 557.7822786 | 0.170546582 |
| homeostatic | 9dpa | 132.8826927 | 165.1737889 | 149.0282408 | 0.315948886 |
| homeostatic | 9dpa | 541.8670911 | 616.8407779 | 579.3539345 | 0.183904766 |
| homeostatic | 9dpa | 106.4355114 | 86.78959384 | 96.61255262 | -0.287488038 |
| homeostatic | 9dpa | 33.33643399 | 43.14345226 | 38.23994312 | 0.37986368 |
| homeostatic | 9dpa | 67.24149641 | 99.40539032 | 83.32344337 | 0.560843215 |
| homeostatic | 9dpa | 174.2796057 | 325.6541614 | 249.9668836 | 0.900791327 |
| homeostatic | 9dpa | 19.20373493 | 45.79192962 | 32.49783228 | 1.256278799 |
| homeostatic | 9dpa | 177.0710133 | 234.7790945 | 205.9250539 | 0.407631717 |
| homeostatic | 9dpa | 164.7479998 | 190.3025101 | 177.525255 | 0.202677276 |
| homeostatic | 9dpa | 41.6322947 | 49.62869981 | 45.63049726 | 0.263496833 |
| homeostatic | 9dpa | 1589.733252 | 1198.703682 | 1394.218467 | -0.408030355 |
| homeostatic | 9dpa | 64.01414942 | 46.43901271 | 55.22658106 | -0.465026977 |
| homeostatic | 9dpa | 145.7186824 | 113.1181414 | 129.4184119 | -0.365781281 |
| homeostatic | 9dpa | 309.8123957 | 260.8444801 | 285.3284379 | -0.248681259 |
| homeostatic | 9dpa | 35.32576106 | 6.867878711 | 21.09681988 | -2.361859249 |

| | | | | | |
|---|---|---|---|---|---|
| homeostatic | 9dpa | 49.45224382 | 85.63591632 | 67.54408007 | 0.787492031 |
| homeostatic | 9dpa | 250.7869518 | 153.9805828 | 202.3837673 | -0.702400634 |
| homeostatic | 9dpa | 44.37056923 | 30.91101331 | 37.64079127 | -0.535578525 |
| homeostatic | 9dpa | 10.23420151 | 24.95277444 | 17.59348798 | 1.286282038 |
| homeostatic | 9dpa | 964.1405058 | 787.2681547 | 875.7043302 | -0.290842411 |
| homeostatic | 9dpa | 30.45715129 | 67.73404156 | 49.09559642 | 1.153757465 |
| homeostatic | 9dpa | 56.18721842 | 79.58246238 | 67.8848404 | 0.508317271 |
| homeostatic | 9dpa | 34.71340998 | 13.6817587 | 24.19758434 | -1.341536511 |
| homeostatic | 9dpa | 3496.382646 | 3790.244135 | 3643.31339 | 0.116309641 |
| homeostatic | 9dpa | 39.23260171 | 24.29525945 | 31.76393058 | -0.700987619 |
| homeostatic | 9dpa | 1186.219985 | 1339.273965 | 1262.746975 | 0.175282834 |
| homeostatic | 9dpa | 69.25020476 | 28.08780108 | 48.66900292 | -1.302209504 |
| homeostatic | 9dpa | 62.63902568 | 89.01006215 | 75.82454391 | 0.509045738 |
| homeostatic | 9dpa | 127.0716404 | 110.8414396 | 118.95654 | -0.193813717 |
| homeostatic | 9dpa | 27.416745 | 47.86966309 | 37.64320405 | 0.807434729 |
| homeostatic | 9dpa | 78.88114776 | 42.43842416 | 60.65978596 | -0.895283219 |
| homeostatic | 9dpa | 44.81509873 | 26.57005479 | 35.69257676 | -0.755938751 |
| homeostatic | 9dpa | 1295.014641 | 1455.712776 | 1375.363709 | 0.168876118 |
| homeostatic | 9dpa | 551.2925747 | 464.8030309 | 508.0478028 | -0.246459256 |
| homeostatic | 9dpa | 101.0779102 | 36.72547385 | 68.90169202 | -1.457736255 |
| homeostatic | 9dpa | 35.34113919 | 47.52345009 | 41.43229464 | 0.415336048 |
| homeostatic | 9dpa | 411.6818952 | 216.8841352 | 314.2830152 | -0.925627189 |
| homeostatic | 9dpa | 31.07506076 | 17.50553754 | 24.29029915 | -0.820559256 |
| homeostatic | 9dpa | 73.50613399 | 54.52413472 | 64.01513436 | -0.434124147 |
| homeostatic | 9dpa | 790.767382 | 732.336974 | 761.552178 | -0.107285241 |
| homeostatic | 9dpa | 2462.669825 | 2302.508539 | 2382.589182 | -0.095286608 |
| homeostatic | 9dpa | 18.49821221 | 61.95705907 | 40.22763564 | 1.74435285 |
| homeostatic | 9dpa | 117.3759579 | 148.9591703 | 133.1675641 | 0.337349298 |
| homeostatic | 9dpa | 590.3264494 | 421.797642 | 506.0620457 | -0.484533244 |
| homeostatic | 9dpa | 562.8583769 | 481.5309895 | 522.1946832 | -0.22637962 |
| homeostatic | 9dpa | 40.8440468 | 17.09782036 | 28.97093358 | -1.261885021 |
| homeostatic | 9dpa | 62.87277583 | 234.6817048 | 148.7772403 | 1.900421512 |
| homeostatic | 9dpa | 40.02358607 | 101.357117 | 70.69035152 | 1.338712531 |
| homeostatic | 9dpa | 62.63202085 | 79.09136389 | 70.86169237 | 0.340502414 |
| homeostatic | 9dpa | 89.88761517 | 57.64225089 | 73.76493303 | -0.648881274 |
| homeostatic | 9dpa | 27.59312174 | 51.73397584 | 39.66354879 | 0.906102311 |
| homeostatic | 9dpa | 119.8016021 | 97.22514771 | 108.5133749 | -0.311544271 |
| homeostatic | 9dpa | 28.90863187 | 17.90946828 | 23.40905008 | -0.678085983 |
| homeostatic | 9dpa | 346.0264778 | 303.1678087 | 324.5971432 | -0.189970945 |
| homeostatic | 9dpa | 54.23080307 | 31.84320645 | 43.03700476 | -0.772144577 |
| homeostatic | 9dpa | 64.62095306 | 50.95491673 | 57.78793489 | -0.341312145 |
| homeostatic | 9dpa | 249.5006204 | 197.7518506 | 223.6262355 | -0.336895884 |
| homeostatic | 9dpa | 44.57654547 | 34.85283247 | 39.71468897 | -0.369752476 |
| homeostatic | 9dpa | 325.0282487 | 261.9780908 | 293.5031697 | -0.313961449 |
| homeostatic | 9dpa | 805.8356664 | 685.5066873 | 745.6711768 | -0.233849972 |

| | | | | | |
|---|---|---|---|---|---|
| homeostatic | 9dpa | 52.58836817 | 41.97517965 | 47.28177391 | -0.312221229 |
| homeostatic | 9dpa | 254.4304129 | 178.5477536 | 216.4890833 | -0.514303048 |
| homeostatic | 9dpa | 82.01288303 | 103.2122097 | 92.61254638 | 0.325177567 |
| homeostatic | 9dpa | 149.0181974 | 115.147489 | 132.0828432 | -0.369285345 |
| homeostatic | 9dpa | 61.06955548 | 47.52738803 | 54.29847176 | -0.357051147 |
| homeostatic | 9dpa | 107.5890363 | 93.63366032 | 100.6113483 | -0.206647972 |
| homeostatic | 9dpa | 66.75003895 | 39.94136989 | 53.34570442 | -0.745551697 |
| homeostatic | 9dpa | 249.8988738 | 166.2210473 | 208.0599605 | -0.585525944 |
| homeostatic | 9dpa | 425.953419 | 469.2185967 | 447.5860078 | 0.144933128 |
| homeostatic | 9dpa | 37.78327452 | 28.04634066 | 32.91480759 | -0.439950185 |
| homeostatic | 9dpa | 26.72035117 | 49.4168831 | 38.06861714 | 0.889954154 |
| homeostatic | 9dpa | 148.7870261 | 111.389822 | 130.0884241 | -0.41660814 |
| homeostatic | 9dpa | 366.8941231 | 423.9258708 | 395.4099969 | 0.207838269 |
| homeostatic | 9dpa | 974.6058624 | 1128.400863 | 1051.503363 | 0.21260009 |
| homeostatic | 9dpa | 252.1579191 | 288.3161675 | 270.2370433 | 0.197222952 |
| homeostatic | 9dpa | 48.32538242 | 33.35310709 | 40.83924476 | -0.537213974 |
| homeostatic | 9dpa | 73.84959323 | 29.93635415 | 51.89297369 | -1.303289338 |
| homeostatic | 9dpa | 43.00784521 | 34.96145753 | 38.98465137 | -0.295932038 |
| homeostatic | 9dpa | 1503.304181 | 1797.463059 | 1650.38362 | 0.25793699 |
| homeostatic | 9dpa | 106.1919075 | 134.0395363 | 120.1157219 | 0.332162625 |
| homeostatic | 9dpa | 64.15454413 | 52.35682223 | 58.25568318 | -0.300819704 |
| homeostatic | 9dpa | 107.3639425 | 170.3271443 | 138.8455434 | 0.663687126 |
| homeostatic | 9dpa | 211.0914767 | 56.28135314 | 133.6864149 | -1.907501059 |
| homeostatic | 9dpa | 71.87789229 | 42.05669685 | 56.96729457 | -0.762666998 |
| homeostatic | 9dpa | 320.267242 | 266.1617179 | 293.2144799 | -0.264983213 |
| homeostatic | 9dpa | 22.63419985 | 31.78329802 | 27.20874893 | 0.476667838 |
| homeostatic | 9dpa | 85.80280354 | 10.51889527 | 48.1608494 | -3.021387769 |
| homeostatic | 9dpa | 61.58793284 | 39.4391348 | 50.51353382 | -0.648912461 |
| homeostatic | 9dpa | 162.3535173 | 256.2228621 | 209.2881897 | 0.656978251 |
| homeostatic | 9dpa | 205.7685148 | 231.8397412 | 218.804128 | 0.175314242 |
| homeostatic | 9dpa | 512.2019907 | 623.4775807 | 567.8397857 | 0.284104294 |
| homeostatic | 9dpa | 53.38094949 | 43.78181396 | 48.58138172 | -0.267520779 |
| homeostatic | 9dpa | 136.9601682 | 94.96865138 | 115.9644098 | -0.523346575 |
| homeostatic | 9dpa | 45.69434958 | 69.4142153 | 57.55428244 | 0.604167758 |
| homeostatic | 9dpa | 71.24339157 | 61.58121831 | 66.41230494 | -0.21122185 |
| homeostatic | 9dpa | 93.57232316 | 106.0346909 | 99.80350703 | 0.172443165 |
| homeostatic | 9dpa | 40.61622705 | 28.29451921 | 34.45537313 | -0.534795805 |
| homeostatic | 9dpa | 1204.720357 | 1058.646108 | 1131.683233 | -0.185284925 |
| homeostatic | 9dpa | 58.01742179 | 77.80258725 | 67.91000452 | 0.420033434 |
| homeostatic | 9dpa | 170.5457982 | 221.2511883 | 195.8984933 | 0.3748406 |
| homeostatic | 9dpa | 2731.185063 | 2982.886008 | 2857.035535 | 0.127687202 |
| homeostatic | 9dpa | 4.509983497 | 36.71246244 | 20.61122297 | 3.016742257 |
| homeostatic | 9dpa | 160.1519751 | 98.68423055 | 129.4181028 | -0.694318524 |
| homeostatic | 9dpa | 67.35351513 | 46.60463179 | 56.97907346 | -0.524908183 |
| homeostatic | 9dpa | 111.7197695 | 138.3568181 | 125.0382938 | 0.310147781 |

| | | | | | |
|---|---|---|---|---|---|
| homeostatic | 9dpa | 10.62479723 | 26.78286297 | 18.7038301 | 1.327954226 |
| homeostatic | 9dpa | 34.63718572 | 24.61573122 | 29.62645847 | -0.49132158 |
| homeostatic | 9dpa | 28.74192557 | 101.705281 | 65.22360329 | 1.823591431 |
| homeostatic | 9dpa | 739.6279386 | 1320.004768 | 1029.816353 | 0.835557709 |
| homeostatic | 9dpa | 202.007833 | 178.838289 | 190.423061 | -0.165154898 |
| homeostatic | 9dpa | 442.1016462 | 251.6454051 | 346.8735257 | -0.812648966 |
| homeostatic | 9dpa | 66.61736913 | 45.23994171 | 55.92865542 | -0.564766114 |
| homeostatic | 9dpa | 161.8399731 | 217.3618972 | 189.6009351 | 0.425637459 |
| homeostatic | 9dpa | 714.5790154 | 773.8144713 | 744.1967433 | 0.11702653 |
| homeostatic | 9dpa | 120.3756387 | 85.80361926 | 103.089629 | -0.481406894 |
| homeostatic | 9dpa | 27.49056461 | 16.63008837 | 22.06032649 | -0.712892601 |
| homeostatic | 9dpa | 46.53833205 | 37.53641143 | 42.03737174 | -0.312167737 |
| homeostatic | 9dpa | 183.211442 | 153.2408737 | 168.2261579 | -0.250762348 |
| homeostatic | 9dpa | 20.62280085 | 39.55262008 | 30.08771046 | 0.949911476 |
| homeostatic | 9dpa | 4464.390511 | 4716.062606 | 4590.226559 | 0.078937781 |
| homeostatic | 9dpa | 90.72992531 | 61.35647697 | 76.04320114 | -0.562194036 |
| homeostatic | 9dpa | 76.98292472 | 65.46888724 | 71.22590598 | -0.231025697 |
| homeostatic | 9dpa | 232.4050504 | 215.5150098 | 223.9600301 | -0.108760855 |
| homeostatic | 9dpa | 98.07815291 | 18.00028543 | 58.03921917 | -2.446450742 |
| homeostatic | 9dpa | 66.13384627 | 96.38563062 | 81.25973845 | 0.542838946 |
| homeostatic | 9dpa | 25.79004299 | 36.81407416 | 31.30205858 | 0.513936199 |
| homeostatic | 9dpa | 39.94941694 | 11.85111569 | 25.90026631 | -1.76124679 |
| homeostatic | 9dpa | 124.3520567 | 111.855865 | 118.1039609 | -0.156872502 |
| homeostatic | 9dpa | 187.1880425 | 171.5483005 | 179.3681715 | -0.127744841 |
| homeostatic | 9dpa | 23.1732693 | 2.838432056 | 13.00585068 | -3.005829137 |
| homeostatic | 9dpa | 106.4077598 | 94.54214489 | 100.4749523 | -0.173161474 |
| homeostatic | 9dpa | 110.2792286 | 147.8052223 | 129.0422255 | 0.424135808 |
| homeostatic | 9dpa | 83.57149803 | 10.68586186 | 47.12867994 | -2.960576204 |
| homeostatic | 9dpa | 37.63614986 | 50.99736439 | 44.31675712 | 0.428854968 |
| homeostatic | 9dpa | 111.0789284 | 132.3528921 | 121.7159102 | 0.256706475 |
| homeostatic | 9dpa | 40.18626984 | 67.56300264 | 53.87463624 | 0.752536438 |
| homeostatic | 9dpa | 97.35307101 | 58.32550159 | 77.8392863 | -0.734644833 |
| homeostatic | 9dpa | 553.4948383 | 605.5834157 | 579.539127 | 0.133279524 |
| homeostatic | 9dpa | 19.01133191 | 42.71375792 | 30.86254492 | 1.167914011 |
| homeostatic | 9dpa | 34.88151514 | 27.49977358 | 31.19064436 | -0.349386987 |
| homeostatic | 9dpa | 84.31076515 | 96.47004099 | 90.39040307 | 0.201834547 |
| homeostatic | 9dpa | 272.2721161 | 161.7302198 | 217.001168 | -0.752012532 |
| homeostatic | 9dpa | 59.73702638 | 151.4201862 | 105.5786063 | 1.342574174 |
| homeostatic | 9dpa | 91.40792325 | 36.32510384 | 63.86651355 | -1.32659166 |
| homeostatic | 9dpa | 4745.882505 | 4486.770864 | 4616.326685 | -0.080056191 |
| homeostatic | 9dpa | 79.21662801 | 68.55278431 | 73.88470616 | -0.206242222 |
| homeostatic | 9dpa | 35.97408451 | 59.18567975 | 47.57988213 | 0.715058801 |
| homeostatic | 9dpa | 87.24442375 | 25.9726747 | 56.60854922 | -1.748621924 |
| homeostatic | 9dpa | 34.60488027 | 58.78276184 | 46.69382106 | 0.756466856 |
| homeostatic | 9dpa | 28.59709329 | 98.58228509 | 63.58968919 | 1.787551515 |

| | | | | | |
|---|---|---|---|---|---|
| homeostatic | 9dpa | 42.97352739 | 76.40671637 | 59.69012188 | 0.831282825 |
| homeostatic | 9dpa | 171.5399702 | 217.4612666 | 194.5006184 | 0.341159079 |
| homeostatic | 9dpa | 385.5579448 | 267.1295262 | 326.3437355 | -0.529430222 |
| homeostatic | 9dpa | 28.74005743 | 41.14998882 | 34.94502313 | 0.527246566 |
| homeostatic | 9dpa | 44.53495642 | 31.68180284 | 38.10837963 | -0.505030068 |
| homeostatic | 9dpa | 69.33534355 | 114.0029364 | 91.66913997 | 0.714788693 |
| homeostatic | 9dpa | 151.0190632 | 122.2579986 | 136.6385309 | -0.303134266 |
| homeostatic | 9dpa | 53.34918967 | 41.9610858 | 47.65513773 | -0.339072315 |
| homeostatic | 9dpa | 15.53072231 | 74.99719341 | 45.26395786 | 2.273643074 |
| homeostatic | 9dpa | 168.7979285 | 212.3175392 | 190.5577338 | 0.325632344 |
| homeostatic | 9dpa | 10.12666375 | 34.22107318 | 22.17386847 | 1.751938067 |
| homeostatic | 9dpa | 303.6796227 | 199.6418947 | 251.6607587 | -0.606352091 |
| homeostatic | 9dpa | 3287.573205 | 3519.393421 | 3403.483313 | 0.099363964 |
| homeostatic | 9dpa | 123.7025999 | 102.0992466 | 112.9009232 | -0.277746548 |
| homeostatic | 9dpa | 424.5098798 | 371.6980617 | 398.1039707 | -0.193507197 |
| homeostatic | 9dpa | 39.38882329 | 61.17402561 | 50.28142445 | 0.628489594 |
| homeostatic | 9dpa | 42.25218022 | 64.35012626 | 53.30115324 | 0.611426406 |
| homeostatic | 9dpa | 105.5374695 | 55.36246981 | 80.44996966 | -0.925208752 |
| homeostatic | 9dpa | 126.355639 | 89.28903428 | 107.8223366 | -0.501598769 |
| homeostatic | 9dpa | 419.2944296 | 386.1577947 | 402.7261122 | -0.112313927 |
| homeostatic | 9dpa | 914.3832124 | 1062.932438 | 988.6578253 | 0.216789345 |
| homeostatic | 9dpa | 3.882680577 | 30.44071276 | 17.16169667 | 2.97555653 |
| homeostatic | 9dpa | 862.8812943 | 949.9893086 | 906.4353014 | 0.140850894 |
| homeostatic | 9dpa | 226.0156217 | 199.3237038 | 212.6696627 | -0.183366708 |
| homeostatic | 9dpa | 77.547821 | 14.5958821 | 46.07185155 | -2.410338955 |
| homeostatic | 9dpa | 164.648627 | 291.2596035 | 227.9541153 | 0.824440556 |
| homeostatic | 9dpa | 2.338481216 | 34.88744254 | 18.61296188 | 3.89891824 |
| homeostatic | 9dpa | 684.8988498 | 784.24673 | 734.5727899 | 0.195565211 |
| homeostatic | 9dpa | 512.3082358 | 293.7002378 | 403.0042368 | -0.804104049 |
| homeostatic | 9dpa | 28.99226122 | 46.99378488 | 37.99302305 | 0.686616701 |
| homeostatic | 9dpa | 85.72540379 | 49.59340128 | 67.65940253 | -0.788134485 |
| homeostatic | 9dpa | 37.81292999 | 86.45814279 | 62.13553639 | 1.191630169 |
| homeostatic | 9dpa | 200.9266517 | 146.8296095 | 173.8781306 | -0.453306067 |
| homeostatic | 9dpa | 58.82779161 | 74.03680168 | 66.43229665 | 0.330787612 |
| homeostatic | 9dpa | 414.8436849 | 464.2775768 | 439.5606308 | 0.159319528 |
| homeostatic | 9dpa | 117.8698201 | 151.9252222 | 134.8975211 | 0.368542506 |
| homeostatic | 9dpa | 23.79543054 | 38.82073448 | 31.30808251 | 0.702817161 |
| homeostatic | 9dpa | 76.78148961 | 97.65281767 | 87.21715364 | 0.356482156 |
| homeostatic | 9dpa | 76.89735864 | 133.7478958 | 105.3226272 | 0.797770222 |
| homeostatic | 9dpa | 64.970355 | 40.41397105 | 52.69216303 | -0.680351863 |
| homeostatic | 9dpa | 325.5723809 | 380.6094576 | 353.0909192 | 0.229265095 |
| homeostatic | 9dpa | 87.99411753 | 124.5959314 | 106.2950245 | 0.497302747 |
| homeostatic | 9dpa | 89.40146836 | 124.0348222 | 106.7181453 | 0.470746716 |
| homeostatic | 9dpa | 107.1878455 | 13.46576259 | 60.32680404 | -2.99242565 |
| homeostatic | 9dpa | 444.7422949 | 286.265283 | 365.5037889 | -0.637074192 |

| | | | | | |
|---|---|---|---|---|---|
| homeostatic | 9dpa | 73.28592969 | 62.05330611 | 67.6696179 | -0.240711539 |
| homeostatic | 9dpa | 66.08039713 | 25.71015841 | 45.89527777 | -1.365808207 |
| homeostatic | 9dpa | 2104.739394 | 2653.898362 | 2379.318878 | 0.334131558 |
| homeostatic | 9dpa | 654.0821111 | 578.0910851 | 616.0865981 | -0.177614912 |
| homeostatic | 9dpa | 30.73977525 | 51.57364578 | 41.15671052 | 0.735755105 |
| homeostatic | 9dpa | 92.10264198 | 58.4643253 | 75.28348364 | -0.648331336 |
| homeostatic | 9dpa | 42.21504193 | 25.72513523 | 33.97008858 | -0.704918257 |
| homeostatic | 9dpa | 470.6329541 | 520.233824 | 495.433389 | 0.142357578 |
| homeostatic | 9dpa | 40.10893014 | 71.0272567 | 55.56809342 | 0.824919015 |
| homeostatic | 9dpa | 608.805117 | 521.2195457 | 565.0123314 | -0.22619678 |
| homeostatic | 9dpa | 33.06933947 | 42.17231872 | 37.62082909 | 0.356890636 |
| homeostatic | 9dpa | 8.79446782 | 44.88575855 | 26.84011318 | 2.344274719 |
| homeostatic | 9dpa | 78.68635476 | 68.47571388 | 73.58103432 | -0.194803216 |
| homeostatic | 9dpa | 393.2915767 | 353.4818036 | 373.3866901 | -0.153015039 |
| homeostatic | 9dpa | 31.06234413 | 21.28929442 | 26.17581927 | -0.5487373 |
| homeostatic | 9dpa | 474.3386484 | 447.3691435 | 460.8538959 | -0.087229571 |
| homeostatic | 9dpa | 168.1996024 | 13.22952114 | 90.71456179 | -3.668119016 |
| homeostatic | 9dpa | 31.34934114 | 107.220278 | 69.28480958 | 1.773161378 |
| homeostatic | 9dpa | 60.62082625 | 48.93179672 | 54.77631148 | -0.321280824 |
| homeostatic | 9dpa | 61.31256403 | 42.17136772 | 51.74196587 | -0.533936026 |
| homeostatic | 9dpa | 30.32014475 | 18.6174804 | 24.46881258 | -0.703049392 |
| homeostatic | 9dpa | 5315.240612 | 4513.28958 | 4914.265096 | -0.235834385 |
| homeostatic | 9dpa | 109.641668 | 134.1478921 | 121.89478 | 0.293918477 |
| homeostatic | 9dpa | 1232.49842 | 1372.045093 | 1302.271757 | 0.1542286 |
| homeostatic | 9dpa | 25.56599508 | 44.49146994 | 35.02873251 | 0.792838031 |
| homeostatic | 9dpa | 22.28992051 | 32.31054588 | 27.3002332 | 0.531838517 |
| homeostatic | 9dpa | 112.6581599 | 79.1932874 | 95.92572365 | -0.509715291 |
| homeostatic | 9dpa | 159.4408422 | 187.2552152 | 173.3480287 | 0.239542606 |
| homeostatic | 9dpa | 47.14261595 | 13.67958242 | 30.41109918 | -1.79289887 |
| homeostatic | 9dpa | 9.254257538 | 29.31932992 | 19.28679373 | 1.659275856 |
| homeostatic | 9dpa | 911.9904056 | 736.1548369 | 824.0726212 | -0.307678318 |
| homeostatic | 9dpa | 43.66730887 | 21.1677722 | 32.41754054 | -1.054610054 |
| homeostatic | 9dpa | 305.6717131 | 247.4012728 | 276.5364929 | -0.300550647 |
| homeostatic | 9dpa | 1454.464861 | 1592.617051 | 1523.540956 | 0.131860305 |
| homeostatic | 9dpa | 234.5182235 | 254.5621034 | 244.5401634 | 0.122295918 |
| homeostatic | 9dpa | 25.29657621 | 135.964021 | 80.63029862 | 2.426330961 |
| homeostatic | 9dpa | 119.6511742 | 229.2644353 | 174.4578048 | 0.937196809 |
| homeostatic | 9dpa | 8207.981026 | 9345.693811 | 8776.837419 | 0.187230369 |
| homeostatic | 9dpa | 147.7036795 | 27.91899188 | 87.81133568 | -2.404219613 |
| homeostatic | 9dpa | 27.01552756 | 46.72532129 | 36.87042443 | 0.791581764 |
| homeostatic | 9dpa | 179.8500282 | 144.6415727 | 162.2458004 | -0.311581065 |
| homeostatic | 9dpa | 88.54406326 | 148.5043947 | 118.524229 | 0.743234338 |
| homeostatic | 9dpa | 500.0343791 | 677.6253305 | 588.8298548 | 0.437888165 |
| homeostatic | 9dpa | 2636.51752 | 2398.909226 | 2517.713373 | -0.135433237 |
| homeostatic | 9dpa | 25.63272297 | 46.72196342 | 36.17734319 | 0.863824167 |

| | | | | | |
|---|---|---|---|---|---|
| homeostatic | 9dpa | 70.1732124 | 60.4454096 | 65.309311 | -0.213311997 |
| homeostatic | 9dpa | 67.89566084 | 51.99097327 | 59.94331705 | -0.391254144 |
| homeostatic | 9dpa | 7.776793071 | 40.20439442 | 23.99059375 | 2.373561429 |
| homeostatic | 9dpa | 135.2931597 | 158.9702723 | 147.131716 | 0.227001404 |
| homeostatic | 9dpa | 73.39010277 | 9.390933632 | 41.3905182 | -2.967693464 |
| homeostatic | 9dpa | 372.9709016 | 468.0190485 | 420.494975 | 0.330300116 |
| homeostatic | 9dpa | 94.0601217 | 125.0339048 | 109.5470132 | 0.416214209 |
| homeostatic | 9dpa | 43.53694713 | 5.310979383 | 24.42396326 | -3.030475136 |
| homeostatic | 9dpa | 1576.181777 | 1329.60904 | 1452.895409 | -0.245237873 |
| homeostatic | 9dpa | 1576.194224 | 1478.560541 | 1527.377382 | -0.091632793 |
| homeostatic | 9dpa | 1521.417914 | 1273.151924 | 1397.284919 | -0.257174771 |
| homeostatic | 9dpa | 48.20947 | 124.6637529 | 86.43661146 | 1.369546972 |
| homeostatic | 9dpa | 24.41518607 | 61.47165807 | 42.94342207 | 1.337155378 |
| homeostatic | 9dpa | 51.90326354 | 42.21916619 | 47.06121487 | -0.311850133 |
| homeostatic | 9dpa | 177.6863882 | 200.878006 | 189.2821971 | 0.181323222 |
| homeostatic | 9dpa | 46.07205793 | 163.7414222 | 104.90674 | 1.828319006 |
| homeostatic | 9dpa | 32.74656065 | 9.277319599 | 21.01194012 | -1.805137219 |
| homeostatic | 9dpa | 255.2505853 | 177.5378357 | 216.3942105 | -0.524301654 |
| homeostatic | 9dpa | 145.5585471 | 27.54738999 | 86.55296853 | -2.402541502 |
| homeostatic | 9dpa | 28.54099694 | 47.70623825 | 38.1236176 | 0.733470853 |
| homeostatic | 9dpa | 89.25396101 | 51.32542604 | 70.28969353 | -0.79549475 |
| homeostatic | 9dpa | 30.7770118 | 52.75014907 | 41.76358043 | 0.775393986 |
| homeostatic | 9dpa | 37.8508726 | 27.70888581 | 32.7798792 | -0.433853719 |
| homeostatic | 9dpa | 474.7661966 | 449.256951 | 462.0115738 | -0.086378381 |
| homeostatic | 9dpa | 26.60699434 | 35.25736565 | 30.93218 | 0.414068469 |
| homeostatic | 9dpa | 12.08910912 | 60.0503724 | 36.06974076 | 2.311291243 |
| homeostatic | 9dpa | 36.30012079 | 21.68480532 | 28.99246306 | -0.735917055 |
| homeostatic | 9dpa | 52.22558033 | 41.66083629 | 46.94320831 | -0.338621792 |
| homeostatic | 9dpa | 11.38917435 | 57.33827236 | 34.36372335 | 2.333689356 |
| homeostatic | 9dpa | 368.6989599 | 241.6960332 | 305.1974966 | -0.607075018 |
| homeostatic | 9dpa | 5154.771462 | 4136.309669 | 4645.540566 | -0.317743707 |
| homeostatic | 9dpa | 76.08634354 | 139.2013599 | 107.6438517 | 0.869806889 |
| homeostatic | 9dpa | 77.0807169 | 48.63396125 | 62.85733907 | -0.659546447 |
| homeostatic | 9dpa | 197.3864915 | 225.1646817 | 211.2755866 | 0.185999753 |
| homeostatic | 9dpa | 295.7300859 | 361.7474845 | 328.7387852 | 0.287103658 |
| homeostatic | 9dpa | 29.99602959 | 43.80826095 | 36.90214527 | 0.545400196 |
| homeostatic | 9dpa | 203.7525905 | 252.5685312 | 228.1605608 | 0.30644049 |
| homeostatic | 9dpa | 56.94400022 | 33.96363428 | 45.45381725 | -0.737955299 |
| homeostatic | 9dpa | 427.4681334 | 542.7013589 | 485.0847462 | 0.343988473 |
| homeostatic | 9dpa | 66.75218733 | 50.7285313 | 58.74035931 | -0.394573901 |
| homeostatic | 9dpa | 760.1250928 | 830.1885243 | 795.1568086 | 0.126185977 |
| homeostatic | 9dpa | 56.41564026 | 46.56149428 | 51.48856727 | -0.288114453 |
| homeostatic | 9dpa | 206.8329818 | 249.1025769 | 227.9677793 | 0.271922591 |
| homeostatic | 9dpa | 42.34667048 | 5.583798376 | 23.96523443 | -2.925345535 |
| homeostatic | 9dpa | 46.7106665 | 58.13851632 | 52.42459141 | 0.318648439 |

| | | | | | |
|---|---|---|---|---|---|
| homeostatic | 9dpa | 42.16056429 | 27.88102288 | 35.02079359 | -0.592712045 |
| homeostatic | 9dpa | 66.77651008 | 49.65291815 | 58.21471412 | -0.429199169 |
| homeostatic | 9dpa | 25.99562726 | 36.16427102 | 31.07994914 | 0.480864613 |
| homeostatic | 9dpa | 35.06900148 | 54.40534357 | 44.73717252 | 0.634086974 |
| homeostatic | 9dpa | 109.9393151 | 124.1325238 | 117.0359195 | 0.172682015 |
| homeostatic | 9dpa | 67.79332929 | 49.47908862 | 58.63620896 | -0.458839079 |
| homeostatic | 9dpa | 75.42922117 | 117.7596573 | 96.59443922 | 0.639332776 |
| homeostatic | 9dpa | 39.23451818 | 292.1224422 | 165.6784802 | 2.896236995 |
| homeostatic | 9dpa | 93.73658808 | 62.16193417 | 77.94926112 | -0.590688816 |
| homeostatic | 9dpa | 70.47445608 | 119.1024552 | 94.78845565 | 0.75519733 |
| homeostatic | 9dpa | 909.7828192 | 797.8332239 | 853.8080216 | -0.190900527 |
| homeostatic | 9dpa | 118.2875653 | 70.45174055 | 94.36965294 | -0.750689577 |
| homeostatic | 9dpa | 105.8952483 | 86.72303605 | 96.30914218 | -0.283582629 |
| homeostatic | 9dpa | 226.5254407 | 299.6130043 | 263.0692225 | 0.400736397 |
| homeostatic | 9dpa | 203.0713748 | 184.2945815 | 193.6829782 | -0.148330828 |
| homeostatic | 9dpa | 7619.199791 | 8017.016014 | 7818.107902 | 0.073407648 |
| homeostatic | 9dpa | 3582.606711 | 4077.619582 | 3830.113147 | 0.187004752 |
| homeostatic | 9dpa | 45.29902757 | 27.85267783 | 36.5758527 | -0.685336555 |
| homeostatic | 9dpa | 36.16560355 | 49.67223738 | 42.91892046 | 0.445209649 |
| homeostatic | 9dpa | 44.6936251 | 27.12747513 | 35.91055011 | -0.725819954 |
| homeostatic | 9dpa | 243.9946658 | 34.01040829 | 139.002537 | -2.843246633 |
| homeostatic | 9dpa | 34.10641829 | 24.91715042 | 29.51178436 | -0.429620681 |
| homeostatic | 9dpa | 470.444783 | 546.6913805 | 508.5680818 | 0.21638714 |
| homeostatic | 9dpa | 14.30011859 | 29.99694481 | 22.1485317 | 1.062351861 |
| homeostatic | 9dpa | 31.54380427 | 114.33954 | 72.94167213 | 1.856162808 |
| homeostatic | 9dpa | 189.3845193 | 151.8680156 | 170.6262674 | -0.320201012 |
| homeostatic | 9dpa | 1460.667724 | 1357.779285 | 1409.223505 | -0.104353183 |
| homeostatic | 9dpa | 30.01512858 | 70.61949055 | 50.31730957 | 1.236257647 |
| homeostatic | 9dpa | 306.0068659 | 393.2203764 | 349.6136211 | 0.361231763 |
| homeostatic | 9dpa | 23.08521922 | 38.28789363 | 30.68655642 | 0.716391372 |
| homeostatic | 9dpa | 25.36295069 | 38.30720096 | 31.83507583 | 0.588415235 |
| homeostatic | 9dpa | 46.61736446 | 36.01290393 | 41.3151342 | -0.382244402 |
| homeostatic | 9dpa | 53.90008254 | 38.46007976 | 46.18008115 | -0.480059333 |
| homeostatic | 9dpa | 44.61000251 | 32.27638127 | 38.44319189 | -0.463962121 |
| homeostatic | 9dpa | 28.78508145 | 20.99938186 | 24.89223166 | -0.461535104 |
| homeostatic | 9dpa | 76.12084191 | 63.2671746 | 69.69400826 | -0.278924371 |
| homeostatic | 9dpa | 27.44292589 | 13.00330968 | 20.22311778 | -1.09241246 |
| homeostatic | 9dpa | 3215.689853 | 3463.356854 | 3339.523353 | 0.106500685 |
| homeostatic | 9dpa | 378.3378304 | 457.3797108 | 417.8587706 | 0.270770628 |
| homeostatic | 9dpa | 9.706701443 | 73.66191342 | 41.68430743 | 2.926042333 |
| homeostatic | 9dpa | 65.28293275 | 88.15211558 | 76.71752417 | 0.434159773 |
| homeostatic | 9dpa | 46.52018066 | 9.141917409 | 27.83104903 | -2.35238953 |
| homeostatic | 9dpa | 14.60153842 | 31.9435254 | 23.27253191 | 1.134699557 |
| homeostatic | 9dpa | 4293.177337 | 4944.034338 | 4618.605837 | 0.203616676 |
| homeostatic | 9dpa | 183.6421751 | 221.1280928 | 202.3851339 | 0.265570786 |

| | | | | | |
|---|---|---|---|---|---|
| homeostatic | 9dpa | 88.56869852 | 64.39089258 | 76.47979555 | -0.466731924 |
| homeostatic | 9dpa | 5.564274103 | 43.82296473 | 24.69361942 | 2.980346501 |
| homeostatic | 9dpa | 946.0567693 | 848.0283876 | 897.0425784 | -0.157040291 |
| homeostatic | 9dpa | 324.952731 | 272.5795733 | 298.7661522 | -0.254999952 |
| homeostatic | 9dpa | 211.1531643 | 87.02115476 | 149.0871595 | -1.278707425 |
| homeostatic | 9dpa | 748.513501 | 799.7717219 | 774.1426115 | 0.097351788 |
| homeostatic | 9dpa | 52.98070969 | 134.1430831 | 93.56189641 | 1.341148428 |
| homeostatic | 9dpa | 14195.70292 | 17079.2408 | 15637.47186 | 0.266870601 |
| homeostatic | 9dpa | 53.88872898 | 124.1455187 | 89.01712386 | 1.203177291 |
| homeostatic | 9dpa | 321.9798842 | 399.5787332 | 360.7793087 | 0.310474428 |
| homeostatic | 9dpa | 199.4059225 | 153.614588 | 176.5102552 | -0.37484233 |
| homeostatic | 9dpa | 82.74058825 | 48.32310248 | 65.53184536 | -0.77203173 |
| homeostatic | 9dpa | 297.8478567 | 388.9649854 | 343.4064211 | 0.38667121 |
| homeostatic | 9dpa | 253.8404939 | 93.79771429 | 173.8191041 | -1.436225383 |
| homeostatic | 9dpa | 18753.6948 | 21167.43327 | 19960.56404 | 0.174669972 |
| homeostatic | 9dpa | 181.8473965 | 212.5342038 | 197.1908001 | 0.222347594 |
| homeostatic | 9dpa | 117.5389997 | 80.99177175 | 99.26538573 | -0.529552703 |
| homeostatic | 9dpa | 203.3008813 | 168.3475786 | 185.82423 | -0.265440069 |
| homeostatic | 9dpa | 1555.38809 | 1226.565805 | 1390.976948 | -0.342725571 |
| homeostatic | 9dpa | 24.25724688 | 13.82344405 | 19.04034547 | -0.794591745 |
| homeostatic | 9dpa | 352.1565284 | 519.2932258 | 435.7248771 | 0.559337552 |
| homeostatic | 9dpa | 148.5525617 | 57.52400457 | 103.0382832 | -1.366269228 |
| homeostatic | 9dpa | 56.22367061 | 79.25648817 | 67.74007939 | 0.49760379 |
| homeostatic | 9dpa | 72.32434475 | 84.33929709 | 78.33182092 | 0.234739479 |
| homeostatic | 9dpa | 41.77123757 | 99.45438165 | 70.61280961 | 1.250973005 |
| homeostatic | 9dpa | 39.50132459 | 26.81352898 | 33.15742678 | -0.575683467 |
| homeostatic | 9dpa | 1499.64999 | 1157.128236 | 1328.389113 | -0.374746152 |
| homeostatic | 9dpa | 1519.550049 | 1745.953342 | 1632.751695 | 0.201236828 |
| homeostatic | 9dpa | 24060.586 | 66850.99681 | 45455.79141 | 1.474263762 |
| homeostatic | 9dpa | 195.3518538 | 146.9085775 | 171.1302157 | -0.412967735 |
| homeostatic | 9dpa | 19.50090975 | 30.57281992 | 25.03686484 | 0.665839796 |
| homeostatic | 9dpa | 37.95891789 | 10.81998828 | 24.38945309 | -1.80475596 |
| homeostatic | 9dpa | 23377.66856 | 25833.51593 | 24605.59224 | 0.144186958 |
| homeostatic | 9dpa | 188.1602257 | 139.6901918 | 163.9252088 | -0.432505228 |
| homeostatic | 9dpa | 89.03869577 | 17.48186722 | 53.26028149 | -2.348123481 |
| homeostatic | 9dpa | 18.94865728 | 52.14314143 | 35.54589935 | 1.458648377 |
| homeostatic | 9dpa | 231.4866752 | 180.3731983 | 205.9299367 | -0.358442112 |
| homeostatic | 9dpa | 121.7550653 | 181.536576 | 151.6458206 | 0.579159706 |
| homeostatic | 9dpa | 405.3387396 | 482.6323306 | 443.9855351 | 0.250770071 |
| homeostatic | 9dpa | 594.1925923 | 565.8383807 | 580.0154865 | -0.075094324 |
| homeostatic | 9dpa | 34.15666318 | 255.097673 | 144.6271681 | 2.9009368 |
| homeostatic | 9dpa | 154.612082 | 128.0305904 | 141.3213362 | -0.278205862 |
| homeostatic | 9dpa | 161.48569 | 133.8494458 | 147.6675679 | -0.275581149 |
| homeostatic | 9dpa | 14.56432377 | 42.92536206 | 28.74484292 | 1.55666124 |
| homeostatic | 9dpa | 32.07952182 | 12.90942139 | 22.4944716 | -1.318040571 |

| | | | | | |
|---|---|---|---|---|---|
| homeostatic | 9dpa | 302.9336101 | 240.0532482 | 271.4934292 | -0.334910521 |
| homeostatic | 9dpa | 404.6398912 | 478.8529444 | 441.7464178 | 0.239824882 |
| homeostatic | 9dpa | 3421.334395 | 3676.473993 | 3548.904194 | 0.103567043 |
| homeostatic | 9dpa | 70.71033134 | 28.31732979 | 49.51383057 | -1.313577592 |
| homeostatic | 9dpa | 35.93769013 | 46.16538911 | 41.05153962 | 0.352897488 |
| homeostatic | 9dpa | 66.47369916 | 26.94066695 | 46.70718305 | -1.303258327 |
| homeostatic | 9dpa | 47.0537708 | 115.1580584 | 81.10591459 | 1.291760668 |
| homeostatic | 9dpa | 129.3619515 | 98.63899637 | 114.0004739 | -0.398747839 |
| homeostatic | 9dpa | 50.71701877 | 34.89579925 | 42.80640901 | -0.536814677 |
| homeostatic | 9dpa | 129.00861 | 115.3928483 | 122.2007292 | -0.167983087 |
| homeostatic | 9dpa | 120.3227313 | 67.71628136 | 94.01950632 | -0.833695258 |
| homeostatic | 9dpa | 109.4541239 | 59.63358709 | 84.54385549 | -0.869209141 |
| homeostatic | 9dpa | 3522.715593 | 2981.952991 | 3252.334292 | -0.239985779 |
| homeostatic | 9dpa | 240.4976052 | 217.0229146 | 228.7602599 | -0.156358116 |
| homeostatic | 9dpa | 356.1796198 | 533.75825 | 444.9689349 | 0.582851685 |
| homeostatic | 9dpa | 341.3068322 | 318.0962562 | 329.7015442 | -0.106591508 |
| homeostatic | 9dpa | 3167.560002 | 2974.620301 | 3071.090152 | -0.090277941 |
| homeostatic | 9dpa | 90.25739447 | 76.4800691 | 83.36873179 | -0.236328441 |
| homeostatic | 9dpa | 16.73693321 | 59.04255633 | 37.88974477 | 1.821139257 |
| homeostatic | 9dpa | 141.0878427 | 160.8680277 | 150.9779352 | 0.185735923 |
| homeostatic | 9dpa | 65.74839747 | 83.80023363 | 74.77431555 | 0.35230046 |
| homeostatic | 9dpa | 226.6288768 | 162.7917932 | 194.710335 | -0.479859977 |
| homeostatic | 9dpa | 42.25248094 | 58.46569288 | 50.35908691 | 0.473054638 |
| homeostatic | 9dpa | 107.3944071 | 139.2238436 | 123.3091253 | 0.375602672 |
| homeostatic | 9dpa | 124.0014887 | 71.80094139 | 97.90121502 | -0.795078996 |
| homeostatic | 9dpa | 122.4120626 | 101.7325779 | 112.0723203 | -0.276754308 |
| homeostatic | 9dpa | 10.01569338 | 49.75644535 | 29.88606937 | 2.314356679 |
| homeostatic | 9dpa | 85.64460167 | 32.10491572 | 58.87475869 | -1.420307148 |
| homeostatic | 9dpa | 27.07022627 | 71.08241198 | 49.07631913 | 1.389846804 |
| homeostatic | 9dpa | 558.8832697 | 493.6070642 | 526.2451669 | -0.183164331 |
| homeostatic | 9dpa | 15.51128627 | 26.12550783 | 20.81839705 | 0.737679241 |
| homeostatic | 9dpa | 190.735134 | 125.731701 | 158.2334175 | -0.599272183 |
| homeostatic | 9dpa | 337.5314693 | 380.1949985 | 358.8632339 | 0.169004327 |
| homeostatic | 9dpa | 66.03875681 | 51.7545243 | 58.89664055 | -0.342984999 |
| homeostatic | 9dpa | 446.5374546 | 697.326006 | 571.9317303 | 0.643486313 |
| homeostatic | 9dpa | 37.89201339 | 28.36951691 | 33.13076515 | -0.430369974 |
| homeostatic | 9dpa | 57.44684708 | 16.80599534 | 37.12642121 | -1.771748122 |
| homeostatic | 9dpa | 44.73278759 | 60.0057264 | 52.369257 | 0.427347996 |
| homeostatic | 9dpa | 100.4622084 | 119.0354159 | 109.7488121 | 0.251192334 |
| homeostatic | 9dpa | 13.5112248 | 100.1979867 | 56.85460574 | 2.890692287 |
| homeostatic | 9dpa | 37.57360568 | 21.06519136 | 29.31939852 | -0.849179998 |
| homeostatic | 9dpa | 63.81770516 | 51.60867042 | 57.71318779 | -0.289269449 |
| homeostatic | 9dpa | 41.14453867 | 64.01769644 | 52.58111756 | 0.636101796 |
| homeostatic | 9dpa | 53.31825101 | 82.13874991 | 67.72850046 | 0.621701933 |
| homeostatic | 9dpa | 222.5732838 | 296.9450673 | 259.7591756 | 0.414143751 |

| | | | | | |
|---|---|---|---|---|---|
| homeostatic | 9dpa | 2745.854065 | 3216.84719 | 2981.350627 | 0.228099064 |
| homeostatic | 9dpa | 22.15614936 | 33.06152707 | 27.60883822 | 0.560131396 |
| homeostatic | 9dpa | 29.40792684 | 39.83243446 | 34.62018065 | 0.443710435 |
| homeostatic | 9dpa | 18.76129222 | 31.59069116 | 25.17599169 | 0.757144634 |
| homeostatic | 9dpa | 67.76803156 | 20.90107791 | 44.33455474 | -1.69134806 |
| homeostatic | 9dpa | 42.63193016 | 52.96194725 | 47.7969387 | 0.315409419 |
| homeostatic | 9dpa | 155.3489248 | 135.9399374 | 145.6444311 | -0.202906752 |
| homeostatic | 9dpa | 153.7982877 | 102.5650234 | 128.1816555 | -0.584539046 |
| homeostatic | 9dpa | 179.7811566 | 111.1835887 | 145.4823727 | -0.694123084 |
| homeostatic | 9dpa | 88.28535754 | 121.0137046 | 104.6495311 | 0.457899301 |
| homeostatic | 9dpa | 1208.12363 | 1103.572066 | 1155.847848 | -0.131708011 |
| homeostatic | 9dpa | 32.61656376 | 25.87101006 | 29.24378691 | -0.337988339 |
| homeostatic | 9dpa | 111.2962965 | 95.83490249 | 103.5655995 | -0.220203684 |
| homeostatic | 9dpa | 58.11633584 | 24.93086871 | 41.52360228 | -1.214397091 |
| homeostatic | 9dpa | 3202.283406 | 2212.739588 | 2707.511497 | -0.532988596 |
| homeostatic | 9dpa | 183.1092978 | 141.669755 | 162.3895264 | -0.369264366 |
| homeostatic | 9dpa | 65.16850326 | 42.5605764 | 53.86453983 | -0.6109072 |
| homeostatic | 9dpa | 81.83602171 | 68.98938024 | 75.41270097 | -0.25473243 |
| homeostatic | 9dpa | 11.95223732 | 55.84825544 | 33.90024638 | 2.223714677 |
| homeostatic | 9dpa | 50.6279967 | 31.31226517 | 40.97013093 | -0.67871503 |
| homeostatic | 9dpa | 5.637479372 | 42.10126748 | 23.86937343 | 2.894544126 |
| homeostatic | 9dpa | 54.42827053 | 36.56340684 | 45.49583869 | -0.571182502 |
| homeostatic | 9dpa | 33.28011923 | 458.5456146 | 245.9128669 | 3.78451544 |
| homeostatic | 9dpa | 96.08894235 | 56.43118931 | 76.26006583 | -0.76627553 |
| homeostatic | 9dpa | 10054.31677 | 8040.130222 | 9047.223494 | -0.32240403 |
| homeostatic | 9dpa | 14.14405067 | 66.35608128 | 40.25006598 | 2.232260047 |
| homeostatic | 9dpa | 34.0028038 | 25.87580892 | 29.93930636 | -0.380065326 |
| homeostatic | 9dpa | 203.5828116 | 175.2538869 | 189.4183492 | -0.212693381 |
| homeostatic | 9dpa | 91.48605097 | 117.5160065 | 104.5010287 | 0.366545732 |
| homeostatic | 9dpa | 92.47875361 | 80.37362468 | 86.42618915 | -0.207997151 |
| homeostatic | 9dpa | 108.6439572 | 176.9346097 | 142.7892834 | 0.701792565 |
| homeostatic | 9dpa | 208.28451 | 81.38317562 | 144.8338428 | -1.354604189 |
| homeostatic | 9dpa | 54.50154603 | 142.3743256 | 98.43793581 | 1.384525957 |
| homeostatic | 9dpa | 114.849789 | 128.0525603 | 121.4511746 | 0.15210619 |
| homeostatic | 9dpa | 37.25548992 | 30.03933616 | 33.64741304 | -0.308799319 |
| homeostatic | 9dpa | 39.54130147 | 55.78450638 | 47.66290392 | 0.496134599 |
| homeostatic | 9dpa | 45.32675469 | 33.30622143 | 39.31648806 | -0.45433207 |
| homeostatic | 9dpa | 9.814286058 | 34.00685213 | 21.91056909 | 1.787338408 |
| homeostatic | 9dpa | 54.89647737 | 80.79850504 | 67.84749121 | 0.550944321 |
| homeostatic | 9dpa | 29.94427368 | 42.73639282 | 36.34033325 | 0.512763546 |
| homeostatic | 9dpa | 162.5884888 | 195.6967423 | 179.1426156 | 0.270209583 |
| homeostatic | 9dpa | 116.2493344 | 46.45364861 | 81.35149149 | -1.31885199 |
| homeostatic | 9dpa | 150.4833958 | 180.0057124 | 165.2445541 | 0.251705359 |
| homeostatic | 9dpa | 632.2848025 | 448.602962 | 540.4438822 | -0.495603642 |
| homeostatic | 9dpa | 27.23055345 | 34.73498807 | 30.98277076 | 0.359811653 |

| | | | | | |
|---|---|---|---|---|---|
| homeostatic | 9dpa | 1265.950934 | 1182.404934 | 1224.177934 | -0.096544136 |
| homeostatic | 9dpa | 42.90609692 | 31.02994832 | 36.96802262 | -0.453812672 |
| homeostatic | 9dpa | 279.5597378 | 329.4034212 | 304.4815795 | 0.238579416 |
| homeostatic | 9dpa | 209.8586433 | 272.7210948 | 241.289869 | 0.378207474 |
| homeostatic | 9dpa | 219.1614557 | 365.4963759 | 292.3289158 | 0.737898329 |
| homeostatic | 9dpa | 527.986761 | 635.0652273 | 581.5259942 | 0.268189269 |
| homeostatic | 9dpa | 693.9094268 | 767.415018 | 730.6622224 | 0.148041166 |
| homeostatic | 9dpa | 933.365296 | 867.7324604 | 900.5488782 | -0.103616966 |
| homeostatic | 9dpa | 171.8598599 | 138.0513629 | 154.9556114 | -0.311772646 |
| homeostatic | 9dpa | 66.6525652 | 5.175964338 | 35.91426477 | -3.678342144 |
| homeostatic | 9dpa | 2039.994109 | 1765.066629 | 1902.530369 | -0.209144182 |
| homeostatic | 9dpa | 108.2859518 | 187.454177 | 147.8700644 | 0.792192847 |
| homeostatic | 9dpa | 68.75364724 | 50.09507525 | 59.42436124 | -0.461125699 |
| homeostatic | 9dpa | 76.56843019 | 36.22178517 | 56.39510768 | -1.077020192 |
| homeostatic | 9dpa | 187.018892 | 107.5851803 | 147.3020362 | -0.79731353 |
| homeostatic | 9dpa | 103.2194733 | 26.5855861 | 64.90252972 | -1.953982883 |
| homeostatic | 9dpa | 86.183236 | 101.6181418 | 93.90068892 | 0.231418704 |
| homeostatic | 9dpa | 222.6922052 | 199.4930966 | 211.0926509 | -0.149985696 |
| homeostatic | 9dpa | 50.33982095 | 59.29891751 | 54.81936923 | 0.243194712 |
| homeostatic | 9dpa | 84.2331654 | 119.6965241 | 101.9648448 | 0.503790335 |
| homeostatic | 9dpa | 259.5862026 | 226.0958974 | 242.84105 | -0.204010996 |
| homeostatic | 9dpa | 174.4539344 | 211.3978355 | 192.9258849 | 0.272582505 |
| homeostatic | 9dpa | 122.4879968 | 146.6560225 | 134.5720097 | 0.261045491 |
| homeostatic | 9dpa | 99.83681762 | 80.59735148 | 90.21708455 | -0.314034412 |
| homeostatic | 9dpa | 81.05675852 | 6.344730478 | 43.7007445 | -3.668388111 |
| homeostatic | 9dpa | 67.93063326 | 19.72430626 | 43.82746976 | -1.77762358 |
| homeostatic | 9dpa | 133.1333228 | 81.75884487 | 107.4460838 | -0.705903219 |
| homeostatic | 9dpa | 20.01239915 | 52.77040228 | 36.39140072 | 1.394001197 |
| homeostatic | 9dpa | 386.7498559 | 447.3998449 | 417.0748504 | 0.210637713 |
| homeostatic | 9dpa | 3628.879191 | 4135.41584 | 3882.147516 | 0.188917443 |
| homeostatic | 9dpa | 63.41058882 | 88.94661394 | 76.17860138 | 0.485251314 |
| homeostatic | 9dpa | 38.81280313 | 54.99381683 | 46.90330998 | 0.508195686 |
| homeostatic | 9dpa | 61.65889938 | 98.64647468 | 80.15268703 | 0.673996116 |
| homeostatic | 9dpa | 3.117974954 | 24.98212349 | 14.05004922 | 3.002020655 |
| homeostatic | 9dpa | 235.2675074 | 254.4224493 | 244.8449784 | 0.119734283 |
| homeostatic | 9dpa | 47.26137274 | 24.97619936 | 36.11878605 | -0.919885692 |
| homeostatic | 9dpa | 59.44406047 | 24.6131566 | 42.02860854 | -1.269810823 |
| homeostatic | 9dpa | 115.3426648 | 136.4844268 | 125.9135458 | 0.243967336 |
| homeostatic | 9dpa | 71.66531964 | 308.3841912 | 190.0247554 | 2.105702892 |
| homeostatic | 9dpa | 4162.207362 | 4577.384447 | 4369.795904 | 0.137733233 |
| homeostatic | 9dpa | 284.8538799 | 250.6664264 | 267.7601532 | -0.186004318 |
| homeostatic | 9dpa | 107.5500774 | 176.4114078 | 141.9807426 | 0.715156106 |
| homeostatic | 9dpa | 231.7676614 | 259.3349993 | 245.5513303 | 0.161454924 |
| homeostatic | 9dpa | 15.55063303 | 55.46241391 | 35.50652347 | 1.835751724 |
| homeostatic | 9dpa | 89.48894503 | 78.48408818 | 83.98651661 | -0.184782264 |

| | | | | | |
|---|---|---|---|---|---|
| homeostatic | 9dpa | 541.7735136 | 577.6545662 | 559.7140399 | 0.096588161 |
| homeostatic | 9dpa | 4.676962432 | 35.92746374 | 20.30221308 | 2.941292006 |
| homeostatic | 9dpa | 81.79489469 | 60.11314358 | 70.95401914 | -0.442576693 |
| homeostatic | 9dpa | 185.8802791 | 171.3377459 | 178.6090125 | -0.122775701 |
| homeostatic | 9dpa | 741.9743921 | 890.7768846 | 816.3756383 | 0.264532441 |
| homeostatic | 9dpa | 73.09310451 | 99.04267392 | 86.06788922 | 0.438337509 |
| homeostatic | 9dpa | 44.71398538 | 9.350129126 | 27.03205725 | -2.244866726 |
| homeostatic | 9dpa | 1267.697728 | 1816.170328 | 1541.934028 | 0.518383212 |
| homeostatic | 9dpa | 2827.878991 | 2549.554615 | 2688.716803 | -0.149236966 |
| homeostatic | 9dpa | 40.52341436 | 55.88309903 | 48.20325669 | 0.455995477 |
| homeostatic | 9dpa | 40.52341436 | 55.88309903 | 48.20325669 | 0.455995477 |
| homeostatic | 9dpa | 40.52341436 | 55.88309903 | 48.20325669 | 0.455995477 |
| homeostatic | 9dpa | 454.2017172 | 494.8120324 | 474.5068748 | 0.12928437 |
| homeostatic | 9dpa | 25.92796088 | 7.717238099 | 16.82259949 | -1.743376708 |
| homeostatic | 9dpa | 35.83057915 | 22.72074247 | 29.27566081 | -0.661341636 |
| homeostatic | 9dpa | 126.5289399 | 107.9936097 | 117.2612748 | -0.22829079 |
| homeostatic | 9dpa | 558.8856876 | 600.1817108 | 579.5336992 | 0.100397447 |
| homeostatic | 9dpa | 1165.224741 | 1355.503997 | 1260.364369 | 0.217675301 |
| homeostatic | 9dpa | 4106.310187 | 3739.726062 | 3923.018124 | -0.134478754 |
| homeostatic | 9dpa | 18.57988429 | 60.7088687 | 39.64437649 | 1.705556003 |
| homeostatic | 9dpa | 28.78176923 | 41.49765077 | 35.13971 | 0.543828441 |
| homeostatic | 9dpa | 39.06492526 | 30.81742774 | 34.9411765 | -0.352795024 |
| homeostatic | 9dpa | 136.5079085 | 97.01143648 | 116.7596725 | -0.486124775 |
| homeostatic | 9dpa | 1029.536787 | 1224.421153 | 1126.97897 | 0.251007216 |
| homeostatic | 9dpa | 28.63839521 | 142.5216337 | 85.58001446 | 2.313343884 |
| homeostatic | 9dpa | 67.81601709 | 140.3359033 | 104.0759602 | 1.046967874 |
| homeostatic | 9dpa | 252.3996588 | 161.5133163 | 206.9564876 | -0.644998257 |
| homeostatic | 9dpa | 74.55621245 | 90.34337502 | 82.44979373 | 0.267078913 |
| homeostatic | 9dpa | 34.93905774 | 80.35109657 | 57.64507716 | 1.19857276 |
| homeostatic | 9dpa | 7.275274893 | 52.67507411 | 29.9751745 | 2.8560884 |
| homeostatic | 9dpa | 49.31318498 | 184.2934565 | 116.8033208 | 1.901857773 |
| homeostatic | 9dpa | 155.949642 | 115.5266741 | 135.738158 | -0.426460329 |
| homeostatic | 9dpa | 30.21500063 | 67.34332713 | 48.77916388 | 1.156066875 |
| homeostatic | 9dpa | 1492.614969 | 1387.330586 | 1439.972777 | -0.106203799 |
| homeostatic | 9dpa | 341.2136927 | 255.7346246 | 298.4741587 | -0.414252048 |
| homeostatic | 9dpa | 28.48999913 | 38.80682749 | 33.64841331 | 0.435339939 |
| homeostatic | 9dpa | 162.8118814 | 60.55051471 | 111.6811981 | -1.426548444 |
| homeostatic | 9dpa | 2582.802889 | 2721.952009 | 2652.377449 | 0.076944006 |
| homeostatic | 9dpa | 46.59066525 | 3.506298422 | 25.04848184 | -3.719830102 |
| homeostatic | 9dpa | 117.2236578 | 76.91161424 | 97.06763604 | -0.607439194 |
| homeostatic | 9dpa | 85.9326369 | 65.91147903 | 75.92205796 | -0.384164967 |
| homeostatic | 9dpa | 118.8661729 | 15.59193563 | 67.22905425 | -2.930189715 |
| homeostatic | 9dpa | 59.9197981 | 25.84443139 | 42.88211475 | -1.205916065 |
| homeostatic | 9dpa | 32.29999205 | 40.40421136 | 36.3521017 | 0.321563854 |
| homeostatic | 9dpa | 25.37012319 | 57.40599314 | 41.38805817 | 1.176166371 |

| | | | | | |
|---|---|---|---|---|---|
| homeostatic | 9dpa | 165.4020252 | 130.9816574 | 148.1918413 | -0.334318267 |
| homeostatic | 9dpa | 124.6492083 | 84.67458401 | 104.6618962 | -0.560228851 |
| homeostatic | 9dpa | 94.9706267 | 57.87455762 | 76.42259216 | -0.713065427 |
| homeostatic | 9dpa | 622.7576233 | 542.484686 | 582.6211547 | -0.196123302 |
| homeostatic | 9dpa | 10.85618419 | 34.52967969 | 22.69293194 | 1.66902505 |
| homeostatic | 9dpa | 978.1159117 | 1053.123586 | 1015.619749 | 0.105764142 |
| homeostatic | 9dpa | 30.87328048 | 13.87708334 | 22.37518191 | -1.149214923 |
| homeostatic | 9dpa | 105.4328825 | 73.80199641 | 89.61743943 | -0.513843892 |
| homeostatic | 9dpa | 45672.94603 | 48110.75479 | 46891.85041 | 0.075094458 |
| homeostatic | 9dpa | 48.01843265 | 13.94556447 | 30.98199856 | -1.777330415 |
| homeostatic | 9dpa | 193.4188612 | 170.2857803 | 181.8523208 | -0.191568923 |
| homeostatic | 9dpa | 1044.095969 | 1186.638445 | 1115.367207 | 0.185671882 |
| homeostatic | 9dpa | 355.1325437 | 299.1254523 | 327.128998 | -0.243339449 |
| homeostatic | 9dpa | 9.921963694 | 75.97456759 | 42.94826564 | 2.933345128 |
| homeostatic | 9dpa | 520.0473406 | 408.9791977 | 464.5132691 | -0.348569711 |
| homeostatic | 9dpa | 397.3804379 | 241.2942029 | 319.3373204 | -0.719075272 |
| homeostatic | 9dpa | 66.51026355 | 108.0210038 | 87.26563367 | 0.700532118 |
| homeostatic | 9dpa | 45.82364024 | 37.30074541 | 41.56219283 | -0.289056816 |
| homeostatic | 9dpa | 104.8310361 | 8.014396394 | 56.42271625 | -3.704093064 |
| homeostatic | 9dpa | 67.45082779 | 42.18655842 | 54.81869311 | -0.670626056 |
| homeostatic | 9dpa | 3921.673828 | 4274.686883 | 4098.180356 | 0.124219303 |
| homeostatic | 9dpa | 23.03385287 | 56.27727673 | 39.6555648 | 1.288267868 |
| homeostatic | 9dpa | 23.03385287 | 56.27727673 | 39.6555648 | 1.288267868 |
| homeostatic | 9dpa | 23.03385287 | 56.27727673 | 39.6555648 | 1.288267868 |
| homeostatic | 9dpa | 23.03385287 | 56.27727673 | 39.6555648 | 1.288267868 |
| homeostatic | 9dpa | 26.23132421 | 38.25548714 | 32.24340567 | 0.551898134 |
| homeostatic | 9dpa | 103.902843 | 77.65765736 | 90.7802502 | -0.4266049 |
| homeostatic | 9dpa | 185.0993552 | 138.2068039 | 161.6530796 | -0.419841027 |
| homeostatic | 9dpa | 820.5058941 | 890.2550278 | 855.3804609 | 0.120522963 |
| homeostatic | 9dpa | 960.200218 | 1065.311526 | 1012.755872 | 0.151028598 |
| homeostatic | 9dpa | 87.19608103 | 17.0047092 | 52.10039511 | -2.357080422 |
| homeostatic | 9dpa | 84.3560303 | 51.29660942 | 67.82631986 | -0.720559987 |
| homeostatic | 9dpa | 132.2282875 | 235.8086003 | 184.0184439 | 0.836520834 |
| homeostatic | 9dpa | 86.4628959 | 111.8605697 | 99.16173281 | 0.370320629 |
| homeostatic | 9dpa | 1598.342672 | 1449.33455 | 1523.838611 | -0.141725371 |
| homeostatic | 9dpa | 404.5753944 | 364.3633525 | 384.4693734 | -0.152993229 |
| homeostatic | 9dpa | 285.176772 | 311.7503841 | 298.463578 | 0.132643916 |
| homeostatic | 9dpa | 52.42582768 | 62.6239931 | 57.52491039 | 0.240313153 |
| homeostatic | 9dpa | 52.06778143 | 85.17403673 | 68.62090908 | 0.705430148 |
| homeostatic | 9dpa | 334.7609481 | 369.3856313 | 352.0732897 | 0.143624765 |
| homeostatic | 9dpa | 201.3898233 | 86.32822349 | 143.8590234 | -1.220613001 |
| homeostatic | 9dpa | 52.52538804 | 76.14238508 | 64.33388656 | 0.536337697 |
| homeostatic | 9dpa | 19.848623 | 44.21897091 | 32.03379695 | 1.158674859 |
| homeostatic | 9dpa | 1262.507078 | 1787.426022 | 1524.96655 | 0.501713723 |
| homeostatic | 9dpa | 150.8084404 | 112.9452023 | 131.8768213 | -0.417752289 |

| | | | | | |
|---|---|---|---|---|---|
| homeostatic | 9dpa | 426.9124126 | 452.9246349 | 439.9185238 | 0.089144991 |
| homeostatic | 9dpa | 1508.331222 | 1353.510072 | 1430.920647 | -0.155219106 |
| homeostatic | 9dpa | 61.37628171 | 17.45977391 | 39.41802781 | -1.809796265 |
| homeostatic | 9dpa | 1500.029869 | 1303.667508 | 1401.848688 | -0.203202646 |
| homeostatic | 9dpa | 918.0112934 | 866.7566706 | 892.383982 | -0.080323376 |
| homeostatic | 9dpa | 46.69375125 | 18.20892154 | 32.4513364 | -1.35640146 |
| homeostatic | 9dpa | 77.85502828 | 62.20365471 | 70.0293415 | -0.31451741 |
| homeostatic | 9dpa | 80.68308733 | 68.30209833 | 74.49259283 | -0.238364187 |
| homeostatic | 9dpa | 82.27070143 | 101.5986611 | 91.93468126 | 0.296124613 |
| homeostatic | 9dpa | 15.88151729 | 49.29748228 | 32.58949979 | 1.636350424 |
| homeostatic | 9dpa | 18.18818723 | 137.4228636 | 77.80552541 | 2.917743546 |
| homeostatic | 9dpa | 166.683848 | 246.3348037 | 206.5093259 | 0.566288368 |
| homeostatic | 9dpa | 42.90038445 | 5.843830704 | 24.37210758 | -2.864127824 |
| homeostatic | 9dpa | 53.5437745 | 74.99810763 | 64.27094106 | 0.493672363 |
| homeostatic | 9dpa | 3.882680577 | 21.77227343 | 12.827477 | 2.4909043 |
| homeostatic | 9dpa | 30.34472442 | 22.3872884 | 26.36600641 | -0.419635342 |
| homeostatic | 9dpa | 275.8556297 | 340.8214437 | 308.3385367 | 0.305306833 |
| homeostatic | 9dpa | 186.8926545 | 253.5320155 | 220.212335 | 0.441684673 |
| homeostatic | 9dpa | 27.44288385 | 11.74605443 | 19.59446914 | -1.234415078 |
| homeostatic | 9dpa | 71.92190047 | 29.84759445 | 50.88474746 | -1.267754123 |
| homeostatic | 9dpa | 970.3290086 | 845.2988556 | 907.8139321 | -0.200265076 |
| homeostatic | 9dpa | 145.718294 | 187.2728119 | 166.4955529 | 0.364910559 |
| homeostatic | 9dpa | 58.08247958 | 78.99915254 | 68.54081606 | 0.441526061 |
| homeostatic | 9dpa | 32.46502843 | 50.34353162 | 41.40428002 | 0.629066704 |
| homeostatic | 9dpa | 192.7856079 | 210.6990735 | 201.7423407 | 0.13097014 |
| homeostatic | 9dpa | 66.38635119 | 21.06804451 | 43.72719785 | -1.649738803 |
| homeostatic | 9dpa | 6.235949909 | 29.80571334 | 18.02083162 | 2.255761435 |
| homeostatic | 9dpa | 899.9965224 | 1001.632021 | 950.8142718 | 0.155692037 |
| homeostatic | 9dpa | 4967.060299 | 4354.17892 | 4660.619609 | -0.189716175 |
| homeostatic | 9dpa | 11.67618183 | 38.13002838 | 24.90310511 | 1.713006965 |
| homeostatic | 9dpa | 39.60275743 | 14.23525439 | 26.91900591 | -1.468935854 |
| homeostatic | 9dpa | 264.2320041 | 308.2882879 | 286.260146 | 0.225670513 |
| homeostatic | 9dpa | 86.91478547 | 73.18977939 | 80.05228243 | -0.248750633 |
| homeostatic | 9dpa | 59.15101007 | 4.675064563 | 31.91303732 | -3.652179917 |
| homeostatic | 9dpa | 202.4351507 | 253.9571204 | 228.1961355 | 0.328481486 |
| homeostatic | 9dpa | 66.44576853 | 83.73208816 | 75.08892835 | 0.321821355 |
| homeostatic | 9dpa | 1078.739897 | 1025.017588 | 1051.878742 | -0.074737918 |
| homeostatic | 9dpa | 240.4539315 | 318.9407352 | 279.6973334 | 0.408347962 |
| homeostatic | 9dpa | 151.6287517 | 182.8019706 | 167.2153611 | 0.265530056 |
| homeostatic | 9dpa | 749.3183104 | 682.4886125 | 715.9034615 | -0.136795247 |
| homeostatic | 9dpa | 92.4535609 | 119.2986526 | 105.8761067 | 0.372121306 |
| homeostatic | 9dpa | 35705.22075 | 32068.53343 | 33886.87709 | -0.154982826 |
| homeostatic | 9dpa | 109.1512141 | 56.60677743 | 82.87899576 | -0.946056031 |
| homeostatic | 9dpa | 29.91495195 | 22.74354147 | 26.32924671 | -0.401249209 |
| homeostatic | 9dpa | 303.3943127 | 230.6133414 | 267.003827 | -0.39753388 |

| | | | | | |
|---|---|---|---|---|---|
| homeostatic | 9dpa | 101.5883747 | 83.89565105 | 92.74201286 | -0.269585934 |
| homeostatic | 9dpa | 162.9052843 | 124.3919849 | 143.6486346 | -0.385704255 |
| homeostatic | 9dpa | 165.5150895 | 144.476374 | 154.9957317 | -0.1895915 |
| homeostatic | 9dpa | 288.6523191 | 311.1312265 | 299.8917728 | 0.114829674 |
| homeostatic | 9dpa | 1171.068571 | 1380.496856 | 1275.782713 | 0.236923005 |
| homeostatic | 9dpa | 55.78482224 | 46.13775589 | 50.96128907 | -0.257402818 |
| homeostatic | 9dpa | 151.0652006 | 169.7119393 | 160.3885699 | 0.172500055 |
| homeostatic | 9dpa | 11.41778672 | 39.00997724 | 25.21388198 | 1.774201667 |
| homeostatic | 9dpa | 307.0373775 | 225.4147951 | 266.2260863 | -0.443651444 |
| homeostatic | 9dpa | 190.6882647 | 158.4114158 | 174.5498403 | -0.273615829 |
| homeostatic | 9dpa | 78.92516582 | 124.5269532 | 101.7260595 | 0.661393136 |
| homeostatic | 9dpa | 1465.038704 | 1363.770795 | 1414.404749 | -0.101218472 |
| homeostatic | 9dpa | 84.65178194 | 63.69475108 | 74.17326651 | -0.406204218 |
| homeostatic | 9dpa | 55.79661988 | 44.81567144 | 50.30614566 | -0.327309798 |
| homeostatic | 9dpa | 19.62944949 | 65.36376872 | 42.49660911 | 1.735595355 |
| homeostatic | 9dpa | 160.5084566 | 93.46739423 | 126.9879254 | -0.779918269 |
| homeostatic | 9dpa | 46.04255459 | 31.99452952 | 39.01854206 | -0.511439677 |
| homeostatic | 9dpa | 215.0978132 | 153.3622153 | 184.2300143 | -0.488997935 |
| homeostatic | 9dpa | 133.1562272 | 58.29839979 | 95.72731348 | -1.188499562 |
| homeostatic | 9dpa | 117.339556 | 161.9330758 | 139.6363159 | 0.462757083 |
| homeostatic | 9dpa | 206.9755382 | 161.5743741 | 184.2749561 | -0.354526601 |
| homeostatic | 9dpa | 434.6213551 | 471.9328159 | 453.2770855 | 0.122700219 |
| homeostatic | 9dpa | 15.14336681 | 35.77481892 | 25.45909286 | 1.238208621 |
| homeostatic | 9dpa | 86.24800339 | 17.6984587 | 51.97323104 | -2.278388451 |
| homeostatic | 9dpa | 1922.293383 | 512.8016763 | 1217.547529 | -1.906108865 |
| homeostatic | 9dpa | 727.5654427 | 919.4230077 | 823.4942252 | 0.337483537 |
| homeostatic | 9dpa | 248.1683704 | 270.9657832 | 259.5670768 | 0.135593126 |
| homeostatic | 9dpa | 60.50093564 | 94.83142601 | 77.66618083 | 0.642847331 |
| homeostatic | 9dpa | 722.417428 | 527.7424007 | 625.0799144 | -0.453853663 |
| homeostatic | 9dpa | 33.24925893 | 45.61513191 | 39.43219542 | 0.449765773 |
| homeostatic | 9dpa | 35.22043461 | 16.46559354 | 25.84301408 | -1.091432521 |
| homeostatic | 9dpa | 1701.871215 | 2185.234874 | 1943.553044 | 0.360415165 |
| homeostatic | 9dpa | 19.06844092 | 33.44884124 | 26.25864108 | 0.804936163 |
| homeostatic | 9dpa | 361.8129753 | 322.1879734 | 342.0004744 | -0.162654311 |
| homeostatic | 9dpa | 138.4423384 | 121.4452428 | 129.9437906 | -0.188446501 |
| homeostatic | 9dpa | 40.85783715 | 57.51131018 | 49.18457367 | 0.483407784 |
| homeostatic | 9dpa | 118.9653347 | 83.17095417 | 101.0681444 | -0.521408059 |
| homeostatic | 9dpa | 25.32009029 | 7.645376031 | 16.48273316 | -1.716630148 |
| homeostatic | 9dpa | 48.26777682 | 38.68239116 | 43.47508399 | -0.317353813 |
| homeostatic | 9dpa | 99.64992419 | 87.6097401 | 93.62983215 | -0.182140532 |
| homeostatic | 9dpa | 71.15918798 | 45.97774097 | 58.56846447 | -0.626167139 |
| homeostatic | 9dpa | 104.8717521 | 87.13806392 | 96.00490803 | -0.256631428 |
| homeostatic | 9dpa | 477.3829791 | 549.8344004 | 513.6086897 | 0.202319759 |
| homeostatic | 9dpa | 109.9831571 | 137.5325874 | 123.7578722 | 0.314258349 |
| homeostatic | 9dpa | 32.42116302 | 20.7002292 | 26.56069611 | -0.645516217 |

| | | | | | |
|---|---|---|---|---|---|
| homeostatic | 9dpa | 14.32066845 | 47.74198135 | 31.0313249 | 1.734321678 |
| homeostatic | 9dpa | 44.7514471 | 9.343905815 | 27.04767646 | -2.256983591 |
| homeostatic | 9dpa | 28.83755349 | 44.2959818 | 36.56676764 | 0.608315173 |
| homeostatic | 9dpa | 66.64206243 | 20.99423927 | 43.81815085 | -1.664850896 |
| homeostatic | 9dpa | 45.55142328 | 33.24810072 | 39.399762 | -0.453614669 |
| homeostatic | 9dpa | 1132.432221 | 1223.530004 | 1177.981112 | 0.112923161 |
| homeostatic | 9dpa | 44.48693185 | 21.57009374 | 33.0285128 | -1.054360517 |
| homeostatic | 9dpa | 15.01105128 | 31.39118358 | 23.20111743 | 1.066155208 |
| homeostatic | 9dpa | 39.31995869 | 11.41017483 | 25.36506676 | -1.788322113 |
| homeostatic | 9dpa | 888.9516914 | 972.3845872 | 930.6681393 | 0.130143988 |
| homeostatic | 9dpa | 1079.463979 | 995.777958 | 1037.620969 | -0.11748702 |
| homeostatic | 9dpa | 452.1575537 | 376.481481 | 414.3195174 | -0.26618349 |
| homeostatic | 9dpa | 78.26228491 | 56.97487365 | 67.61857928 | -0.463237092 |
| homeostatic | 9dpa | 62.42795961 | 25.91355079 | 44.1707552 | -1.265788598 |
| homeostatic | 9dpa | 103.1068396 | 88.81088784 | 95.95886374 | -0.225411491 |
| homeostatic | 9dpa | 412.1992418 | 461.6047822 | 436.902012 | 0.167134088 |
| homeostatic | 9dpa | 231.9195218 | 135.190158 | 183.5548399 | -0.77760331 |
| homeostatic | 9dpa | 87.14599785 | 11.67521479 | 49.41060632 | -2.900969399 |
| homeostatic | 9dpa | 37.89872144 | 49.36948256 | 43.634102 | 0.363611475 |
| homeostatic | 9dpa | 510.3375065 | 473.5439119 | 491.9407092 | -0.108183569 |
| homeostatic | 9dpa | 54.28870986 | 36.7772035 | 45.53295668 | -0.567378913 |
| homeostatic | 9dpa | 80.2154863 | 93.47979004 | 86.84763817 | 0.211630041 |
| homeostatic | 9dpa | 37.77118318 | 22.50871542 | 30.1399493 | -0.749920372 |
| homeostatic | 9dpa | 170.9953232 | 140.9681743 | 155.9817487 | -0.281621243 |
| homeostatic | 9dpa | 582.4494289 | 522.450502 | 552.4499654 | -0.154935754 |
| homeostatic | 9dpa | 74.1806235 | 59.78006154 | 66.98034252 | -0.298481998 |
| homeostatic | 9dpa | 35.73682885 | 59.57113183 | 47.65398034 | 0.7343853 |
| homeostatic | 9dpa | 98.85944632 | 75.77368768 | 87.316567 | -0.389514884 |
| homeostatic | 9dpa | 53.00178721 | 42.65085207 | 47.82631964 | -0.315504024 |
| homeostatic | 9dpa | 44.01568396 | 24.90392425 | 34.4598041 | -0.806563663 |
| homeostatic | 9dpa | 42.97885199 | 57.10485942 | 50.0418557 | 0.396502346 |
| homeostatic | 9dpa | 524.6902767 | 416.8276518 | 470.7589642 | -0.331978777 |
| homeostatic | 9dpa | 4893.398319 | 4264.081257 | 4578.739788 | -0.198261685 |
| homeostatic | 9dpa | 160.5885662 | 143.6150396 | 152.1018029 | -0.157020509 |
| homeostatic | 9dpa | 704.4226938 | 645.2164509 | 674.8195723 | -0.125856915 |
| homeostatic | 9dpa | 53.49782078 | 92.85598518 | 73.17690298 | 0.798486318 |
| homeostatic | 9dpa | 116.8407789 | 101.4204529 | 109.1306159 | -0.205953788 |
| homeostatic | 9dpa | 74.04922062 | 49.16388011 | 61.60655036 | -0.591964089 |
| homeostatic | 9dpa | 6464.899109 | 5742.520473 | 6103.709791 | -0.170516363 |
| homeostatic | 9dpa | 94.89469034 | 84.13707951 | 89.51588493 | -0.175322711 |
| homeostatic | 9dpa | 54.89276222 | 44.86043824 | 49.87660023 | -0.274816386 |
| homeostatic | 9dpa | 321.6637514 | 351.0283965 | 336.346074 | 0.121212135 |
| homeostatic | 9dpa | 680.7144235 | 736.3781738 | 708.5462987 | 0.113910656 |
| homeostatic | 9dpa | 69.67268942 | 42.64765194 | 56.16017068 | -0.705200655 |
| homeostatic | 9dpa | 42.60991333 | 18.92778509 | 30.76884921 | -1.166940399 |

| | | | | | |
|---|---|---|---|---|---|
| homeostatic | 9dpa | 2996.881938 | 4142.591851 | 3569.736895 | 0.466931015 |
| homeostatic | 9dpa | 117.3206967 | 50.51039212 | 83.91554441 | -1.212125432 |
| homeostatic | 9dpa | 421.1318947 | 384.6401339 | 402.8860143 | -0.135923957 |
| homeostatic | 9dpa | 110.9756913 | 60.99427888 | 85.98498507 | -0.861940435 |
| homeostatic | 9dpa | 31.047969 | 18.90359999 | 24.9757845 | -0.725492258 |
| homeostatic | 9dpa | 2244.668844 | 1916.138616 | 2080.40373 | -0.228805505 |
| homeostatic | 9dpa | 293.379128 | 257.8385445 | 275.6088362 | -0.187650987 |
| homeostatic | 9dpa | 245.8288725 | 353.5544244 | 299.6916485 | 0.523675174 |
| homeostatic | 9dpa | 345.226001 | 290.6888691 | 317.957435 | -0.249472376 |
| homeostatic | 9dpa | 309.9158508 | 215.4495727 | 262.6827117 | -0.527178356 |
| homeostatic | 9dpa | 129.380205 | 115.2834103 | 122.3318077 | -0.17174755 |
| homeostatic | 9dpa | 46.91493979 | 58.12727191 | 52.52110585 | 0.308255157 |
| homeostatic | 9dpa | 50.53521326 | 190.9172681 | 120.7262407 | 1.917387713 |
| homeostatic | 9dpa | 179.2549556 | 250.47523 | 214.8650928 | 0.48215887 |
| homeostatic | 9dpa | 382.9098822 | 313.854318 | 348.3821001 | -0.288022236 |
| homeostatic | 9dpa | 27.415826 | 50.07329702 | 38.74456151 | 0.867995601 |
| homeostatic | 9dpa | 106.8886255 | 75.21266194 | 91.05064373 | -0.507613309 |
| homeostatic | 9dpa | 281.9803746 | 354.5842115 | 318.282293 | 0.329288987 |
| homeostatic | 9dpa | 34.4021747 | 45.16516041 | 39.78366756 | 0.391477289 |
| homeostatic | 9dpa | 21.72612916 | 79.45139428 | 50.58876172 | 1.868276042 |
| homeostatic | 9dpa | 3.833485973 | 28.15317588 | 15.99333093 | 2.867501867 |
| homeostatic | 9dpa | 98.48278984 | 28.09962433 | 63.29120709 | -1.814221411 |
| homeostatic | 9dpa | 252.0617027 | 188.6606744 | 220.3611886 | -0.415982353 |
| homeostatic | 9dpa | 148.7841501 | 105.1147275 | 126.9494388 | -0.500034228 |
| homeostatic | 9dpa | 23.58059569 | 69.56325593 | 46.57192581 | 1.560842636 |
| homeostatic | 9dpa | 243.729625 | 278.6300448 | 261.1798349 | 0.191792126 |
| homeostatic | 9dpa | 5.45645617 | 38.83562316 | 22.14603967 | 2.831917588 |
| homeostatic | 9dpa | 2960.301838 | 3222.593237 | 3091.447538 | 0.122831286 |
| homeostatic | 9dpa | 33.73035377 | 54.0939515 | 43.91215263 | 0.691177052 |
| homeostatic | 9dpa | 321.2441509 | 263.7972753 | 292.5207131 | -0.285461422 |
| homeostatic | 9dpa | 72.53148306 | 9.779142658 | 41.15531286 | -2.897030146 |
| homeostatic | 9dpa | 394.4036934 | 345.1710152 | 369.7873543 | -0.195944029 |
| homeostatic | 9dpa | 215.4532815 | 193.2484239 | 204.3508527 | -0.162531743 |
| homeostatic | 9dpa | 15.81062277 | 52.53365541 | 34.17213909 | 1.730431793 |
| homeostatic | 9dpa | 596.9320216 | 635.7623223 | 616.347172 | 0.086949975 |
| homeostatic | 9dpa | 590.4808184 | 543.2840837 | 566.8824511 | -0.12198683 |
| homeostatic | 9dpa | 17.77893595 | 41.79307543 | 29.78600569 | 1.233568979 |
| homeostatic | 9dpa | 1096.824393 | 978.0582633 | 1037.441328 | -0.166119991 |
| homeostatic | 9dpa | 322.3193614 | 364.01494 | 343.1671507 | 0.17658567 |
| homeostatic | 9dpa | 633.9047821 | 837.5320848 | 735.7184334 | 0.401232028 |
| homeostatic | 9dpa | 68.34789711 | 9.449657956 | 38.89877753 | -2.854160531 |
| homeostatic | 9dpa | 86.64681352 | 76.61811481 | 81.63246416 | -0.173784042 |
| homeostatic | 9dpa | 186.3864577 | 168.490386 | 177.4384219 | -0.150074181 |
| homeostatic | 9dpa | 263.7527788 | 321.0203537 | 292.3865662 | 0.282176554 |
| homeostatic | 9dpa | 1531.707541 | 1307.481112 | 1419.594326 | -0.22926401 |

| | | | | | |
|---|---|---|---|---|---|
| homeostatic | 9dpa | 276.0991825 | 244.4240833 | 260.2616329 | -0.18112234 |
| homeostatic | 9dpa | 63.15791582 | 73.93941661 | 68.54866621 | 0.229293758 |
| homeostatic | 9dpa | 110.6838165 | 32.19801482 | 71.44091565 | -1.78081244 |
| homeostatic | 9dpa | 17.27000308 | 83.05061368 | 50.16030838 | 2.265498813 |
| homeostatic | 9dpa | 208.2364756 | 239.9092858 | 224.0728807 | 0.204071861 |
| homeostatic | 9dpa | 108.5093124 | 14.46711397 | 61.48821317 | -2.907681742 |
| homeostatic | 9dpa | 48.91532551 | 85.67696835 | 67.29614693 | 0.810459558 |
| homeostatic | 9dpa | 52.48657188 | 10.63310568 | 31.55983878 | -2.303011621 |
| homeostatic | 9dpa | 21.5800377 | 107.9347253 | 64.75738152 | 2.321267522 |
| homeostatic | 9dpa | 54.59485556 | 34.8818269 | 44.73834123 | -0.644221532 |
| homeostatic | 9dpa | 1246.421947 | 2302.055877 | 1774.238912 | 0.885106672 |
| homeostatic | 9dpa | 51.6950392 | 38.87713171 | 45.28608546 | -0.416732946 |
| homeostatic | 9dpa | 34.84930407 | 86.61953863 | 60.73442135 | 1.312089339 |
| homeostatic | 9dpa | 68.87775272 | 45.55934153 | 57.21854712 | -0.605666984 |
| homeostatic | 9dpa | 335.3070444 | 253.4218688 | 294.3644566 | -0.402135461 |
| homeostatic | 9dpa | 35.07761099 | 53.47920883 | 44.27840991 | 0.598400618 |
| homeostatic | 9dpa | 49.83603124 | 22.82676379 | 36.33139751 | -1.123794312 |
| homeostatic | 9dpa | 120.6236323 | 95.90383573 | 108.263734 | -0.325962517 |
| homeostatic | 9dpa | 118.4224387 | 139.9152638 | 129.1688513 | 0.251430339 |
| homeostatic | 9dpa | 52.72138316 | 68.26030589 | 60.49084452 | 0.375574935 |
| homeostatic | 9dpa | 515.568076 | 395.4948993 | 455.5314876 | -0.384258482 |
| homeostatic | 9dpa | 809.616547 | 1023.294743 | 916.4556452 | 0.336963829 |
| homeostatic | 9dpa | 37.95315558 | 63.8714287 | 50.91229214 | 0.748467642 |
| homeostatic | 9dpa | 35.67029007 | 29.3843204 | 32.52730523 | -0.296037167 |
| homeostatic | 9dpa | 1824.979045 | 2305.340494 | 2065.159769 | 0.336839602 |
| homeostatic | 9dpa | 32.10160653 | 16.81699798 | 24.45930225 | -0.920505782 |
| homeostatic | 9dpa | 52.13583631 | 10.08474087 | 31.11028859 | -2.379076753 |
| homeostatic | 9dpa | 12.14808585 | 37.63837454 | 24.8932302 | 1.627774256 |
| homeostatic | 9dpa | 169.4001348 | 142.3030594 | 155.8515971 | -0.246225265 |
| homeostatic | 9dpa | 67.54720391 | 42.12073593 | 54.83396992 | -0.678172572 |
| homeostatic | 9dpa | 28.92996237 | 13.614588 | 21.27227518 | -1.102746159 |
| homeostatic | 9dpa | 61.13686008 | 24.87088633 | 43.0038732 | -1.298198822 |
| homeostatic | 9dpa | 179.28061 | 130.7622845 | 155.0214473 | -0.453791736 |
| homeostatic | 9dpa | 182.0965319 | 145.8019827 | 163.9492573 | -0.317341798 |
| homeostatic | 9dpa | 35.68566674 | 13.57117887 | 24.6284228 | -1.386398213 |
| homeostatic | 9dpa | 70.80398556 | 51.23876355 | 61.02137456 | -0.46585004 |
| homeostatic | 9dpa | 35.8725249 | 19.56122785 | 27.71687637 | -0.887993253 |
| homeostatic | 9dpa | 33.63835635 | 118.2539364 | 75.94614636 | 1.814618434 |
| homeostatic | 9dpa | 643.3796348 | 577.2588749 | 610.3192548 | -0.156627101 |
| homeostatic | 9dpa | 368.126833 | 414.7790068 | 391.4529199 | 0.177180575 |
| homeostatic | 9dpa | 33.24728063 | 57.1475652 | 45.19742292 | 0.781193551 |
| homeostatic | 9dpa | 144.1998706 | 96.05409314 | 120.1269819 | -0.588857662 |
| homeostatic | 9dpa | 81.5285638 | 186.1833206 | 133.8559422 | 1.190189267 |
| homeostatic | 9dpa | 7.296803911 | 23.87881917 | 15.58781154 | 1.707547339 |
| homeostatic | 9dpa | 328.3306484 | 258.3901358 | 293.3603921 | -0.344050407 |

| | | | | | |
|---|---|---|---|---|---|
| homeostatic | 9dpa | 19.53943584 | 29.12353695 | 24.33148639 | 0.568877817 |
| homeostatic | 9dpa | 44.06179023 | 34.01783783 | 39.03981403 | -0.374233009 |
| homeostatic | 9dpa | 2548.344475 | 2161.102624 | 2354.72355 | -0.237575137 |
| homeostatic | 9dpa | 62.58695543 | 138.3618122 | 100.4743838 | 1.143540844 |
| homeostatic | 9dpa | 261.712125 | 304.5562307 | 283.1341778 | 0.216873755 |
| homeostatic | 9dpa | 1398.607974 | 1549.436306 | 1474.02214 | 0.147623592 |
| homeostatic | 9dpa | 187.7472987 | 127.4628593 | 157.605079 | -0.561750662 |
| homeostatic | 9dpa | 80.55850635 | 24.32684762 | 52.44267698 | -1.72820092 |
| homeostatic | 9dpa | 168.5725918 | 213.573235 | 191.0729134 | 0.338427013 |
| homeostatic | 9dpa | 75.15457524 | 45.16634963 | 60.16046244 | -0.731140229 |
| homeostatic | 9dpa | 99.52521364 | 133.2423782 | 116.3837959 | 0.417147429 |
| homeostatic | 9dpa | 123.2401347 | 147.3567332 | 135.2984339 | 0.262444803 |
| homeostatic | 9dpa | 89.4467997 | 114.7349996 | 102.0908997 | 0.356505916 |
| homeostatic | 9dpa | 417.7587025 | 456.5666907 | 437.1626966 | 0.133085026 |
| homeostatic | 9dpa | 137.1017226 | 39.47775577 | 88.28973917 | -1.79573878 |
| homeostatic | 9dpa | 41.94765612 | 9.016195943 | 25.48192603 | -2.204707305 |
| homeostatic | 9dpa | 101.1235545 | 119.6609938 | 110.3922741 | 0.242522473 |
| homeostatic | 9dpa | 173.466099 | 73.16505902 | 123.315579 | -1.243960507 |
| homeostatic | 9dpa | 25.28811271 | 81.69089681 | 53.48950476 | 1.692802995 |
| homeostatic | 9dpa | 1159.321655 | 1040.418478 | 1099.870067 | -0.155146136 |
| homeostatic | 9dpa | 61.33950631 | 26.46125362 | 43.90037997 | -1.213655493 |
| homeostatic | 9dpa | 221.2751992 | 327.6417175 | 274.4584583 | 0.564544964 |
| homeostatic | 9dpa | 34.23707815 | 50.74611557 | 42.49159686 | 0.562788938 |
| homeostatic | 9dpa | 107.4285391 | 84.02299754 | 95.72576831 | -0.344771128 |
| homeostatic | 9dpa | 77.00838424 | 66.50707564 | 71.75772994 | -0.211496972 |
| homeostatic | 9dpa | 38.20503038 | 28.64022569 | 33.42262804 | -0.434048619 |
| homeostatic | 9dpa | 109.6091387 | 74.84408915 | 92.22661392 | -0.555054205 |
| homeostatic | 9dpa | 345.0643997 | 303.8558003 | 324.4601 | -0.184333654 |
| homeostatic | 9dpa | 180.940764 | 224.9995302 | 202.9701471 | 0.316628822 |
| homeostatic | 9dpa | 1400.458394 | 1308.841603 | 1354.649998 | -0.096903209 |
| homeostatic | 9dpa | 207.825881 | 168.2656354 | 188.0457582 | -0.310484186 |
| homeostatic | 9dpa | 45.15859959 | 73.97226386 | 59.56543172 | 0.706278478 |
| homeostatic | 9dpa | 46.31602341 | 31.02651902 | 38.67127121 | -0.565928417 |
| homeostatic | 9dpa | 133.1485716 | 53.77129736 | 93.45993449 | -1.303643539 |
| homeostatic | 9dpa | 28.15635117 | 65.58193307 | 46.86914212 | 1.21657293 |
| homeostatic | 9dpa | 355.5367555 | 312.1329177 | 333.8348366 | -0.185741897 |
| homeostatic | 9dpa | 355.5367555 | 312.1329177 | 333.8348366 | -0.185741897 |
| homeostatic | 9dpa | 6.235949909 | 44.32079481 | 25.27837236 | 2.828819993 |
| homeostatic | 9dpa | 161.5626815 | 144.8178419 | 153.1902617 | -0.158587631 |
| homeostatic | 9dpa | 178.2948466 | 65.59382443 | 121.9443355 | -1.43983234 |
| homeostatic | 9dpa | 82.16471997 | 97.7229984 | 89.94385919 | 0.250203645 |
| homeostatic | 9dpa | 22.22879741 | 31.47692703 | 26.85286222 | 0.502999856 |
| homeostatic | 9dpa | 142.4942128 | 179.873658 | 161.1839354 | 0.334638164 |
| homeostatic | 9dpa | 151.4437214 | 190.5008755 | 170.9722984 | 0.327734639 |
| homeostatic | 9dpa | 70.62380018 | 59.7822053 | 65.20300274 | -0.238849513 |

| | | | | | |
|---|---|---|---|---|---|
| homeostatic | 9dpa | 27.30120265 | 20.76368884 | 24.03244574 | -0.385174915 |
| homeostatic | 9dpa | 67.00810474 | 51.89571753 | 59.45191113 | -0.380631294 |
| homeostatic | 9dpa | 471.4608117 | 505.5679699 | 488.5143908 | 0.104407653 |
| homeostatic | 9dpa | 154.8375782 | 185.3749246 | 170.1062514 | 0.259468761 |
| homeostatic | 9dpa | 94.47826656 | 105.2925307 | 99.88539863 | 0.165850245 |
| homeostatic | 9dpa | 1052.909841 | 947.9394181 | 1000.42463 | -0.151653507 |
| homeostatic | 9dpa | 40.7238583 | 30.94014453 | 35.83200142 | -0.40134212 |
| homeostatic | 9dpa | 882.4546085 | 742.3905541 | 812.4225813 | -0.249070187 |
| homeostatic | 9dpa | 1181.269329 | 1439.747079 | 1310.508204 | 0.286571829 |
| homeostatic | 9dpa | 27.61755435 | 96.82837603 | 62.22296519 | 1.809482164 |
| homeostatic | 9dpa | 119.6109478 | 80.88257708 | 100.2467624 | -0.56481719 |
| homeostatic | 9dpa | 24.72734381 | 11.1077288 | 17.9175363 | -1.149399408 |
| homeostatic | 9dpa | 206.1792768 | 255.0689341 | 230.6241054 | 0.309289311 |
| homeostatic | 9dpa | 272.0198161 | 180.0495727 | 226.0346944 | -0.59391263 |
| homeostatic | 9dpa | 96.39875433 | 85.29391903 | 90.84633668 | -0.174809677 |
| homeostatic | 9dpa | 30.12420933 | 46.07908818 | 38.10164875 | 0.616029986 |
| homeostatic | 9dpa | 51.11932847 | 22.72290758 | 36.92111802 | -1.171519122 |
| homeostatic | 9dpa | 45.10008878 | 21.40528902 | 33.2526889 | -1.073650102 |
| homeostatic | 9dpa | 85.18709091 | 57.93371988 | 71.5604054 | -0.562034282 |
| homeostatic | 9dpa | 39.44551496 | 23.18538143 | 31.3154482 | -0.771055004 |
| homeostatic | 9dpa | 1238.937886 | 3750.508135 | 2494.723011 | 1.59799351 |
| homeostatic | 9dpa | 73.68790853 | 92.04689999 | 82.86740426 | 0.329537786 |
| homeostatic | 9dpa | 56.55976407 | 16.55085465 | 36.55530936 | -1.771348271 |
| homeostatic | 9dpa | 6609.804176 | 7257.288845 | 6933.546511 | 0.134839102 |
| homeostatic | 9dpa | 143.1286225 | 157.2879038 | 150.2082631 | 0.131275525 |
| homeostatic | 9dpa | 34.05948845 | 24.40882016 | 29.23415431 | -0.4753965 |
| homeostatic | 9dpa | 25.22077579 | 79.64652422 | 52.43365001 | 1.656723687 |
| homeostatic | 9dpa | 2696.776306 | 2905.088053 | 2800.932179 | 0.107733693 |
| homeostatic | 9dpa | 282.6281956 | 362.7116948 | 322.6699452 | 0.359839478 |
| homeostatic | 9dpa | 12.47189982 | 90.51974429 | 51.49582205 | 2.85954077 |
| homeostatic | 9dpa | 160.4784835 | 145.1385255 | 152.8085045 | -0.153039025 |
| homeostatic | 9dpa | 329.606822 | 205.7274665 | 267.6671443 | -0.682141446 |
| homeostatic | 9dpa | 55.38808224 | 128.4461506 | 91.91711641 | 1.213853969 |
| homeostatic | 9dpa | 156.5573488 | 171.3979526 | 163.9776507 | 0.139492272 |
| homeostatic | 9dpa | 503.1467191 | 542.0816832 | 522.6142011 | 0.110383531 |
| homeostatic | 9dpa | 78.39381248 | 15.97413745 | 47.18397496 | -2.299449082 |
| homeostatic | 9dpa | 27.28658067 | 3.673265014 | 15.47992284 | -2.875191703 |
| homeostatic | 9dpa | 27001.63636 | 32724.94821 | 29863.29228 | 0.277323447 |
| homeostatic | 9dpa | 96.54426053 | 108.9348854 | 102.739573 | 0.167098297 |
| homeostatic | 9dpa | 184.5242378 | 163.9164783 | 174.220358 | -0.180152614 |
| homeostatic | 9dpa | 44.92665106 | 27.75106469 | 36.33885787 | -0.695523094 |
| homeostatic | 9dpa | 78.69852334 | 65.0264379 | 71.86248062 | -0.283738692 |
| homeostatic | 9dpa | 86.83669019 | 117.0875704 | 101.9621303 | 0.438243865 |
| homeostatic | 9dpa | 71.93408824 | 15.48857335 | 43.7113308 | -2.213660472 |
| homeostatic | 9dpa | 300.4208831 | 239.7515988 | 270.0862409 | -0.320198331 |

| | | | | | |
|---|---|---|---|---|---|
| homeostatic | 9dpa | 14.88588722 | 45.95889622 | 30.42239172 | 1.625525867 |
| homeostatic | 9dpa | 12.48004471 | 92.62019273 | 52.55011872 | 2.89249633 |
| homeostatic | 9dpa | 396.9700552 | 342.0747105 | 369.5223828 | -0.212361957 |
| homeostatic | 9dpa | 149.1491445 | 129.9431362 | 139.5461404 | -0.201292023 |
| homeostatic | 9dpa | 504.8476377 | 468.2578435 | 486.5527406 | -0.109377538 |
| homeostatic | 9dpa | 120.798643 | 50.21445048 | 85.50654675 | -1.268401558 |
| homeostatic | 9dpa | 48.26468849 | 39.46819641 | 43.86644245 | -0.298376375 |
| homeostatic | 9dpa | 376.2745117 | 416.1159114 | 396.1952115 | 0.150840824 |
| homeostatic | 9dpa | 90.74535773 | 128.7190909 | 109.7322243 | 0.506686941 |
| homeostatic | 9dpa | 51.5844107 | 33.09589367 | 42.34015219 | -0.640067386 |
| homeostatic | 9dpa | 33.11784621 | 23.14053314 | 28.12918967 | -0.533086645 |
| homeostatic | 9dpa | 30.8030027 | 21.97447218 | 26.38873744 | -0.480559383 |
| homeostatic | 9dpa | 28.69384325 | 36.50346888 | 32.59865606 | 0.32873237 |
| homeostatic | 9dpa | 84.27035426 | 121.4814461 | 102.8759002 | 0.529660106 |
| homeostatic | 9dpa | 36.83256821 | 26.65085724 | 31.74171272 | -0.484206393 |
| homeostatic | 9dpa | 15.84970602 | 72.92938379 | 44.38954491 | 2.201846236 |
| homeostatic | 9dpa | 663.2156363 | 793.7123859 | 728.4640111 | 0.261114118 |
| homeostatic | 9dpa | 56.12123204 | 73.40708047 | 64.76415625 | 0.392786156 |
| homeostatic | 9dpa | 138.0113985 | 119.8382024 | 128.9248005 | -0.209873022 |
| homeostatic | 9dpa | 172.2626551 | 147.1159208 | 159.6892879 | -0.229256066 |
| homeostatic | 9dpa | 124.9890964 | 51.86107192 | 88.42508416 | -1.267807492 |
| homeostatic | 9dpa | 40.2230304 | 33.51593004 | 36.86948022 | -0.278465052 |
| homeostatic | 9dpa | 353.8131812 | 227.3186745 | 290.5659279 | -0.637212566 |
| homeostatic | 9dpa | 58.43211307 | 39.00467043 | 48.71839175 | -0.582541051 |
| homeostatic | 9dpa | 87.67723268 | 37.12262821 | 62.39993044 | -1.243871626 |
| homeostatic | 9dpa | 334.5332735 | 384.1900148 | 359.3616442 | 0.202289151 |
| homeostatic | 9dpa | 23.95063527 | 32.25593425 | 28.10328476 | 0.416946064 |
| homeostatic | 9dpa | 673.3608749 | 743.676328 | 708.5186014 | 0.146639634 |
| homeostatic | 9dpa | 372.9191504 | 339.4360549 | 356.1776027 | -0.137585017 |
| homeostatic | 9dpa | 416.9401285 | 287.4247453 | 352.1824369 | -0.53655828 |
| homeostatic | 9dpa | 17.53106453 | 41.68453621 | 29.60780037 | 1.251519856 |
| homeostatic | 9dpa | 294.4659573 | 390.7152665 | 342.5906119 | 0.408864352 |
| homeostatic | 9dpa | 77.02565473 | 24.05746738 | 50.54156105 | -1.674098015 |
| homeostatic | 9dpa | 39.93628643 | 17.46883991 | 28.70256317 | -1.199620066 |
| homeostatic | 9dpa | 52.48786979 | 38.78300607 | 45.63543793 | -0.450407473 |
| homeostatic | 9dpa | 50.09355915 | 124.4654512 | 87.27950519 | 1.312499051 |
| homeostatic | 9dpa | 80.68370408 | 55.78062174 | 68.23216291 | -0.524801059 |
| homeostatic | 9dpa | 274.3894224 | 318.9940122 | 296.6917173 | 0.221056196 |
| homeostatic | 9dpa | 758.4199025 | 710.907665 | 734.6637838 | -0.090174808 |
| homeostatic | 9dpa | 101.4476119 | 54.74060773 | 78.09410982 | -0.891120364 |
| homeostatic | 9dpa | 63.52486723 | 13.84762309 | 38.68624516 | -2.19429058 |
| homeostatic | 9dpa | 21.99077924 | 77.9957726 | 49.99327592 | 1.828700698 |
| homeostatic | 9dpa | 119.6071032 | 89.38563074 | 104.4963669 | -0.417035809 |
| homeostatic | 9dpa | 34.00485427 | 67.86924984 | 50.93705206 | 0.996830023 |
| homeostatic | 9dpa | 474.5451444 | 614.5807097 | 544.562927 | 0.373911723 |

| | | | | | |
|---|---|---|---|---|---|
| homeostatic | 9dpa | 26.62521114 | 37.61818622 | 32.12169868 | 0.498798876 |
| homeostatic | 9dpa | 46.09968461 | 33.33599487 | 39.71783974 | -0.4853579 |
| homeostatic | 9dpa | 24.62610829 | 3.307380285 | 13.96674429 | -2.895229954 |
| homeostatic | 9dpa | 134.6184056 | 87.78770127 | 111.2030535 | -0.61334994 |
| homeostatic | 9dpa | 77.02847247 | 111.4411864 | 94.23482945 | 0.533419508 |
| homeostatic | 9dpa | 42.35803128 | 26.7497652 | 34.55389824 | -0.666285634 |
| homeostatic | 9dpa | 74.62458247 | 57.30610676 | 65.96534462 | -0.383953706 |
| homeostatic | 9dpa | 133.4403937 | 108.1050621 | 120.7727279 | -0.299765161 |
| homeostatic | 9dpa | 240.0895346 | 267.5542148 | 253.8218747 | 0.152247475 |
| homeostatic | 9dpa | 121.9126709 | 162.3307951 | 142.121733 | 0.416868342 |
| homeostatic | 9dpa | 252.4687341 | 284.5598463 | 268.5142902 | 0.175190757 |
| homeostatic | 9dpa | 33.80982213 | 23.62421602 | 28.71701907 | -0.531171449 |
| homeostatic | 9dpa | 405.0667996 | 486.0559927 | 445.5613961 | 0.265551261 |
| homeostatic | 9dpa | 27.33168194 | 5.660888339 | 16.49628514 | -2.256940839 |
| homeostatic | 9dpa | 63.99396617 | 44.8906656 | 54.44231588 | -0.504955148 |
| homeostatic | 9dpa | 807.2503905 | 924.7301468 | 865.9902687 | 0.195413964 |
| homeostatic | 9dpa | 935.3677552 | 887.1543401 | 911.2610477 | -0.072887381 |
| homeostatic | 9dpa | 96.40564471 | 127.2500098 | 111.8278273 | 0.393551347 |
| homeostatic | 9dpa | 474.5399077 | 521.9270303 | 498.233469 | 0.137225989 |
| homeostatic | 9dpa | 114.343968 | 35.15190904 | 74.74793851 | -1.698867247 |
| homeostatic | 9dpa | 114.343968 | 35.15190904 | 74.74793851 | -1.698867247 |
| homeostatic | 9dpa | 114.343968 | 35.15190904 | 74.74793851 | -1.698867247 |
| homeostatic | 9dpa | 114.343968 | 35.15190904 | 74.74793851 | -1.698867247 |
| homeostatic | 9dpa | 238.1957424 | 175.4385821 | 206.8171622 | -0.439262533 |
| homeostatic | 9dpa | 4977.536397 | 4263.363017 | 4620.449707 | -0.22381408 |
| homeostatic | 9dpa | 41.96666362 | 32.90297803 | 37.43482082 | -0.348659326 |
| homeostatic | 9dpa | 31.58192496 | 70.69327132 | 51.13759814 | 1.163485608 |
| homeostatic | 9dpa | 37.99002311 | 16.89333129 | 27.4416772 | -1.161346998 |
| homeostatic | 9dpa | 48.59417971 | 63.86423133 | 56.22920552 | 0.394899464 |
| homeostatic | 9dpa | 581.7368829 | 445.6893755 | 513.7131292 | -0.385881828 |
| homeostatic | 9dpa | 71.87331596 | 50.85388596 | 61.36360096 | -0.502409026 |
| homeostatic | 9dpa | 161.7546216 | 205.2320029 | 183.4933123 | 0.340219993 |
| homeostatic | 9dpa | 129.2712685 | 54.09914559 | 91.68520702 | -1.25623378 |
| homeostatic | 9dpa | 921.4656292 | 783.7057855 | 852.5857074 | -0.233262543 |
| homeostatic | 9dpa | 17.72303136 | 40.23626888 | 28.97965012 | 1.180793426 |
| homeostatic | 9dpa | 464.2284991 | 421.7131707 | 442.9708349 | -0.141146972 |
| homeostatic | 9dpa | 1888.567134 | 2422.392128 | 2155.479631 | 0.358962027 |
| homeostatic | 9dpa | 63.19847053 | 110.6225449 | 86.91050773 | 0.807842921 |
| homeostatic | 9dpa | 81.85595957 | 70.98864007 | 76.42229982 | -0.215114394 |
| homeostatic | 9dpa | 365.7285556 | 334.9281108 | 350.3283332 | -0.130241057 |
| homeostatic | 9dpa | 96.29444803 | 126.8057884 | 111.5501182 | 0.398845712 |
| homeostatic | 9dpa | 542.9718187 | 442.8486209 | 492.9102198 | -0.291878717 |
| homeostatic | 9dpa | 81.89476318 | 51.03280506 | 66.46378412 | -0.677872105 |
| homeostatic | 9dpa | 39.35696022 | 5.189448813 | 22.27320452 | -2.924310306 |
| homeostatic | 9dpa | 363.6945477 | 395.314337 | 379.5044423 | 0.123199045 |

| | | | | | |
|---|---|---|---|---|---|
| homeostatic | 9dpa | 249.5606834 | 341.4876699 | 295.5241767 | 0.451792366 |
| homeostatic | 9dpa | 235.0385509 | 258.5547936 | 246.7966722 | 0.138125347 |
| homeostatic | 9dpa | 60.88593601 | 8.849229351 | 34.86758268 | -2.774256603 |
| homeostatic | 9dpa | 7.279956316 | 33.60526406 | 20.44261019 | 2.204419216 |
| homeostatic | 9dpa | 7.279956316 | 33.60526406 | 20.44261019 | 2.204419216 |
| homeostatic | 9dpa | 130.2779838 | 26.21375487 | 78.24586934 | -2.309105955 |
| homeostatic | 9dpa | 38.65990714 | 26.75479929 | 32.70735321 | -0.520460705 |
| homeostatic | 9dpa | 31.89383192 | 50.78785564 | 41.34084378 | 0.674816618 |
| homeostatic | 9dpa | 117.9969632 | 24.14225844 | 71.06961081 | -2.293036646 |
| homeostatic | 9dpa | 17.02332724 | 29.95677953 | 23.49005338 | 0.80529478 |
| homeostatic | 9dpa | 300.7922897 | 207.6885923 | 254.240441 | -0.532832939 |
| homeostatic | 9dpa | 97.93499773 | 111.7960325 | 104.8655151 | 0.183260851 |
| homeostatic | 9dpa | 32.33684957 | 2.504498873 | 17.42067422 | -3.67445779 |
| homeostatic | 9dpa | 2000.844367 | 1804.898386 | 1902.871376 | -0.147990788 |
| homeostatic | 9dpa | 570.5631416 | 533.9435745 | 552.253358 | -0.094570575 |
| homeostatic | 9dpa | 472.7297396 | 564.8776664 | 518.803703 | 0.254223852 |
| homeostatic | 9dpa | 2525.636562 | 1905.233387 | 2215.434975 | -0.406495061 |
| homeostatic | 9dpa | 72.50219258 | 14.51087717 | 43.50653488 | -2.322252641 |
| homeostatic | 9dpa | 33.44132643 | 45.82600226 | 39.63366435 | 0.462402457 |
| homeostatic | 9dpa | 52.94512599 | 76.73217853 | 64.83865226 | 0.528285059 |
| homeostatic | 9dpa | 150.140476 | 131.0937244 | 140.6171002 | -0.188822807 |
| homeostatic | 9dpa | 853.3126015 | 1033.970526 | 943.6415639 | 0.276073271 |
| homeostatic | 9dpa | 37.61794884 | 19.57107127 | 28.59451005 | -0.948884376 |
| homeostatic | 9dpa | 7076.028549 | 7924.228644 | 7500.128596 | 0.163574403 |
| homeostatic | 9dpa | 916.7259901 | 843.1290009 | 879.9274955 | -0.119658022 |
| homeostatic | 9dpa | 200.2938351 | 262.9077622 | 231.6007987 | 0.391402002 |
| homeostatic | 9dpa | 1121.544097 | 992.9280032 | 1057.23605 | -0.174411558 |
| homeostatic | 9dpa | 1354.946125 | 1256.7287 | 1305.837412 | -0.107904413 |
| homeostatic | 9dpa | 105.2793754 | 81.11461336 | 93.19699436 | -0.375395498 |
| homeostatic | 9dpa | 175.2816129 | 136.2747516 | 155.7781822 | -0.362797296 |
| homeostatic | 9dpa | 41.62736837 | 64.2858292 | 52.95659878 | 0.624709302 |
| homeostatic | 9dpa | 361.3043979 | 243.9146007 | 302.6094993 | -0.565013452 |
| homeostatic | 9dpa | 56.85699454 | 12.0623991 | 34.45969682 | -2.235987853 |
| homeostatic | 9dpa | 114.5633043 | 45.23261613 | 79.8979602 | -1.340116082 |
| homeostatic | 9dpa | 106.4304199 | 79.92706965 | 93.17874476 | -0.42211688 |
| homeostatic | 9dpa | 483.4008236 | 432.924417 | 458.1626203 | -0.162359164 |
| homeostatic | 9dpa | 25.97292233 | 52.46858734 | 39.22075483 | 1.015377679 |
| homeostatic | 9dpa | 77.16906288 | 66.44184993 | 71.8054564 | -0.212447543 |
| homeostatic | 9dpa | 31.54995945 | 13.16083401 | 22.35539673 | -1.265418775 |
| homeostatic | 9dpa | 790.9558613 | 736.0110439 | 763.4834526 | -0.102953336 |
| homeostatic | 9dpa | 52.06134649 | 81.19755007 | 66.62944828 | 0.641407336 |
| homeostatic | 9dpa | 4670.815085 | 8159.687244 | 6415.251164 | 0.804841947 |
| homeostatic | 9dpa | 89.76932848 | 62.00035204 | 75.88484026 | -0.530673616 |
| homeostatic | 9dpa | 554.6585525 | 610.5962235 | 582.627388 | 0.140694127 |
| homeostatic | 9dpa | 49.72864997 | 63.04397458 | 56.38631228 | 0.335772143 |

| | | | | | |
|---|---|---|---|---|---|
| homeostatic | 9dpa | 19.37154226 | 2.538090171 | 10.95481621 | -2.93739138 |
| homeostatic | 9dpa | 351.0143338 | 382.368817 | 366.6915754 | 0.127084924 |
| homeostatic | 9dpa | 20.19953791 | 33.11417346 | 26.65685569 | 0.71161084 |
| homeostatic | 9dpa | 68.33179666 | 50.49990691 | 59.41585178 | -0.438601472 |
| homeostatic | 9dpa | 3838.557072 | 4256.727 | 4047.642036 | 0.149486659 |
| homeostatic | 9dpa | 139.3199923 | 650.5002915 | 394.9101419 | 2.223334392 |
| homeostatic | 9dpa | 102.3995963 | 145.2919053 | 123.8457508 | 0.50579953 |
| homeostatic | 9dpa | 671.7627435 | 780.3833443 | 726.0730439 | 0.217858325 |
| homeostatic | 9dpa | 70.4694166 | 82.22394847 | 76.34668253 | 0.238922706 |
| homeostatic | 9dpa | 18680.5396 | 19657.62979 | 19169.08469 | 0.073468322 |
| homeostatic | 9dpa | 36.84621956 | 61.71871165 | 49.2824656 | 0.746554454 |
| homeostatic | 9dpa | 110.6846685 | 254.5231519 | 182.6039102 | 1.201529134 |
| homeostatic | 9dpa | 50.00891373 | 39.12935105 | 44.56913239 | -0.349909241 |
| homeostatic | 9dpa | 282.5451558 | 250.1981023 | 266.3716291 | -0.180780962 |
| homeostatic | 9dpa | 30.97247077 | 12.69257454 | 21.83252265 | -1.293411305 |
| homeostatic | 9dpa | 113.3651221 | 175.1238009 | 144.2444615 | 0.62898335 |
| homeostatic | 9dpa | 49.03611747 | 165.3971529 | 107.2166352 | 1.754302576 |
| homeostatic | 9dpa | 74.87569693 | 116.8098509 | 95.84277391 | 0.636822375 |
| homeostatic | 9dpa | 66.53880286 | 26.82015092 | 46.67947689 | -1.312968889 |
| homeostatic | 9dpa | 70.12774301 | 106.6407094 | 88.38422619 | 0.598544321 |
| homeostatic | 9dpa | 33.3956073 | 24.9728978 | 29.18425255 | -0.429501086 |
| homeostatic | 9dpa | 599.8142838 | 547.693558 | 573.7539209 | -0.1280146 |
| homeostatic | 9dpa | 26.81370814 | 62.76498418 | 44.78934616 | 1.225763597 |
| homeostatic | 9dpa | 154.0132924 | 31.78221364 | 92.89775303 | -2.27979931 |
| homeostatic | 9dpa | 1036.590856 | 618.8487989 | 827.7198276 | -0.744637005 |
| homeostatic | 9dpa | 9.24546617 | 62.45578522 | 35.85062569 | 2.752421181 |
| homeostatic | 9dpa | 20.01930331 | 50.94489352 | 35.48209841 | 1.344701354 |
| homeostatic | 9dpa | 165.4060851 | 144.6558471 | 155.0309661 | -0.185167883 |
| homeostatic | 9dpa | 651.1043041 | 527.1810877 | 589.1426959 | -0.303221946 |
| homeostatic | 9dpa | 21.0541106 | 32.65004716 | 26.85207888 | 0.637752046 |
| homeostatic | 9dpa | 134.6241728 | 150.0625792 | 142.343376 | 0.160677768 |
| homeostatic | 9dpa | 43.53597692 | 30.4813085 | 37.00864271 | -0.510246187 |
| homeostatic | 9dpa | 65.64445777 | 40.98275023 | 53.313604 | -0.689903591 |
| homeostatic | 9dpa | 71.79055687 | 102.3366641 | 87.06361046 | 0.511748142 |
| homeostatic | 9dpa | 1812.895821 | 1633.947338 | 1723.42158 | -0.150798126 |
| homeostatic | 9dpa | 49.23731296 | 79.62553955 | 64.43142626 | 0.68960415 |
| homeostatic | 9dpa | 148.7980203 | 238.9201897 | 193.859105 | 0.680555908 |
| homeostatic | 9dpa | 3494.647446 | 2961.51451 | 3228.080978 | -0.238465124 |
| homeostatic | 9dpa | 1229.500388 | 1391.483236 | 1310.491812 | 0.178160505 |
| homeostatic | 9dpa | 49.54572336 | 58.38717792 | 53.96645064 | 0.251662364 |
| homeostatic | 9dpa | 9.263048907 | 30.39021958 | 19.82663424 | 1.717094816 |
| homeostatic | 9dpa | 696.3128753 | 760.9954542 | 728.6541648 | 0.131075171 |
| homeostatic | 9dpa | 36.50922499 | 27.05675786 | 31.78299142 | -0.431344654 |
| homeostatic | 9dpa | 48.04709623 | 6.852843461 | 27.44996985 | -2.811637937 |
| homeostatic | 9dpa | 297.880556 | 122.3851318 | 210.1328439 | -1.284489817 |

| | | | | | |
|---|---|---|---|---|---|
| homeostatic | 9dpa | 47.9367989 | 68.54708935 | 58.24194412 | 0.519058036 |
| homeostatic | 9dpa | 38.72142221 | 64.62061619 | 51.6710192 | 0.734883244 |
| homeostatic | 9dpa | 128.0040759 | 87.62843011 | 107.816253 | -0.542483305 |
| homeostatic | 9dpa | 209.6952814 | 178.047809 | 193.8715452 | -0.233787412 |
| homeostatic | 9dpa | 506.3094832 | 539.3807505 | 522.8451169 | 0.093863914 |
| homeostatic | 9dpa | 25.04103007 | 41.90347091 | 33.47225049 | 0.749594126 |
| homeostatic | 9dpa | 406.3746335 | 377.0188394 | 391.6967365 | -0.105646851 |
| homeostatic | 9dpa | 153.560925 | 136.9240063 | 145.2424656 | -0.162957757 |
| homeostatic | 9dpa | 196.065908 | 173.3232499 | 184.694579 | -0.180463328 |
| homeostatic | 9dpa | 1317.024534 | 1417.580652 | 1367.302593 | 0.1065714 |
| homeostatic | 9dpa | 55.01575694 | 45.71284924 | 50.36430309 | -0.253839085 |
| homeostatic | 9dpa | 124.0348709 | 159.7061754 | 141.8705232 | 0.365578373 |
| homeostatic | 9dpa | 10.76089903 | 51.33501965 | 31.04795934 | 2.254730132 |
| homeostatic | 9dpa | 58.5834005 | 138.837075 | 98.71023776 | 1.244725397 |
| homeostatic | 9dpa | 98.2904006 | 121.9208104 | 110.1056055 | 0.311165338 |
| homeostatic | 9dpa | 29.38559769 | 22.87436704 | 26.12998237 | -0.353122574 |
| homeostatic | 9dpa | 52.91427911 | 186.5850181 | 119.7496486 | 1.816550122 |
| homeostatic | 9dpa | 19.66621441 | 60.86595746 | 40.26608593 | 1.630809606 |
| homeostatic | 9dpa | 233.5687048 | 188.7883457 | 211.1785252 | -0.307804553 |
| homeostatic | 9dpa | 14.6220062 | 33.83812387 | 24.23006504 | 1.207039534 |
| homeostatic | 9dpa | 1006.967386 | 923.6997511 | 965.3335686 | -0.125704635 |
| homeostatic | 9dpa | 5.976118662 | 42.27818513 | 24.1271519 | 2.822148979 |
| homeostatic | 9dpa | 149.5922888 | 116.8100052 | 133.201147 | -0.359682431 |
| homeostatic | 9dpa | 594.7174448 | 677.3706858 | 636.0440653 | 0.189239289 |
| homeostatic | 9dpa | 45.67752735 | 14.59892535 | 30.13822635 | -1.643699031 |
| homeostatic | 9dpa | 90.74428272 | 103.5440702 | 97.14417644 | 0.185949731 |
| homeostatic | 9dpa | 202.3094095 | 182.1678964 | 192.238653 | -0.151900469 |
| homeostatic | 9dpa | 95.2841852 | 121.3943718 | 108.3392785 | 0.351620109 |
| homeostatic | 9dpa | 65.84989869 | 35.34613401 | 50.59801635 | -0.898655283 |
| homeostatic | 9dpa | 173.3782813 | 195.7667007 | 184.572491 | 0.177885773 |
| homeostatic | 9dpa | 39.40763058 | 27.45236114 | 33.42999586 | -0.524348717 |
| homeostatic | 9dpa | 7.53510614 | 33.2182642 | 20.37668517 | 2.139896482 |
| homeostatic | 9dpa | 354.7156779 | 287.1801353 | 320.9479066 | -0.30389146 |
| homeostatic | 9dpa | 10.83316428 | 30.11800492 | 20.4755846 | 1.473273562 |
| homeostatic | 9dpa | 720.2232329 | 825.2707216 | 772.7469772 | 0.198432778 |
| homeostatic | 9dpa | 121.23803 | 103.2354243 | 112.2367271 | -0.232940327 |
| homeostatic | 9dpa | 60.11688706 | 46.72423744 | 53.42056225 | -0.362694712 |
| homeostatic | 9dpa | 41.80254777 | 12.5417031 | 27.17212543 | -1.741469511 |
| homeostatic | 9dpa | 47.76867466 | 34.27262966 | 41.02065216 | -0.478933442 |
| homeostatic | 9dpa | 335.4338765 | 365.4172195 | 350.425548 | 0.126754191 |
| homeostatic | 9dpa | 115.5549278 | 35.37570939 | 75.46531859 | -1.704697748 |
| homeostatic | 9dpa | 168.5900559 | 244.5495357 | 206.5697958 | 0.535184705 |
| homeostatic | 9dpa | 25.25476028 | 41.37327611 | 33.31401819 | 0.711912694 |
| homeostatic | 9dpa | 371.6536815 | 408.2935544 | 389.9736179 | 0.131976502 |
| homeostatic | 9dpa | 40.33525634 | 25.35482579 | 32.84504107 | -0.662382043 |

| | | | | | |
|---|---|---|---|---|---|
| homeostatic | 9dpa | 53.58612994 | 81.43934322 | 67.51273658 | 0.596924503 |
| homeostatic | 9dpa | 156.4241394 | 110.606369 | 133.5152542 | -0.497180173 |
| homeostatic | 9dpa | 79.10412672 | 91.13053101 | 85.11732886 | 0.201876234 |
| homeostatic | 9dpa | 373.8750213 | 307.4418083 | 340.6584148 | -0.284591678 |
| homeostatic | 9dpa | 351.8894085 | 149.0277032 | 250.4585558 | -1.239401748 |
| homeostatic | 9dpa | 1149.189237 | 1276.188611 | 1212.688924 | 0.152461956 |
| homeostatic | 9dpa | 10.39997215 | 32.87356756 | 21.63676985 | 1.658501254 |
| homeostatic | 9dpa | 107.6822967 | 95.54373409 | 101.6130154 | -0.183845122 |
| homeostatic | 9dpa | 314.2370696 | 250.370594 | 282.3038318 | -0.330844937 |
| homeostatic | 9dpa | 32.55102951 | 22.94644992 | 27.74873972 | -0.49085372 |
| homeostatic | 9dpa | 72.31900244 | 42.25500662 | 57.28700453 | -0.777349652 |
| homeostatic | 9dpa | 189.5037052 | 221.8373182 | 205.6705117 | 0.232089925 |
| homeostatic | 9dpa | 144.3894168 | 94.28233072 | 119.3358738 | -0.620151004 |
| homeostatic | 9dpa | 668.0938472 | 821.3328887 | 744.7133679 | 0.297992021 |
| homeostatic | 9dpa | 75.3380449 | 15.68161491 | 45.50982991 | -2.264614599 |
| homeostatic | 9dpa | 109.5575987 | 43.48206916 | 76.51983391 | -1.331549338 |
| homeostatic | 9dpa | 45.71240217 | 19.65110959 | 32.68175588 | -1.220234472 |
| homeostatic | 9dpa | 33.72952078 | 18.8767998 | 26.30316029 | -0.856423439 |
| homeostatic | 9dpa | 29.76589108 | 140.7739709 | 85.26993098 | 2.239666173 |
| homeostatic | 9dpa | 115.4108514 | 93.2108012 | 104.3108263 | -0.31274773 |
| homeostatic | 9dpa | 66.25439131 | 104.5419322 | 85.39816175 | 0.653930676 |
| homeostatic | 9dpa | 22.0105147 | 39.768496 | 30.88950535 | 0.853948929 |
| homeostatic | 9dpa | 170.849204 | 192.6314083 | 181.7403061 | 0.171309816 |
| homeostatic | 9dpa | 89.52599883 | 100.7513454 | 95.13867214 | 0.171339659 |
| homeostatic | 9dpa | 102.280746 | 69.80692841 | 86.04383722 | -0.555208404 |
| homeostatic | 9dpa | 65.44847766 | 37.00784266 | 51.22816016 | -0.821475131 |
| homeostatic | 9dpa | 183.3484422 | 145.6068127 | 164.4776274 | -0.328610116 |
| homeostatic | 9dpa | 25.94340296 | 3.553326239 | 14.7483646 | -2.871159999 |
| homeostatic | 9dpa | 139.1051123 | 166.7046921 | 152.9049022 | 0.2558973 |
| homeostatic | 9dpa | 11.39532999 | 35.92237745 | 23.65885372 | 1.659522859 |
| homeostatic | 9dpa | 27.26756327 | 35.97025499 | 31.61890913 | 0.412780706 |
| homeostatic | 9dpa | 83.29227842 | 97.58306259 | 90.43767051 | 0.218965757 |
| homeostatic | 9dpa | 77.97674028 | 49.07192139 | 63.52433084 | -0.677520774 |
| homeostatic | 9dpa | 52.41143395 | 74.23428207 | 63.32285801 | 0.491378032 |
| homeostatic | 9dpa | 454.5147661 | 381.7948625 | 418.1548143 | -0.254093847 |
| homeostatic | 9dpa | 58.66283012 | 37.56194673 | 48.11238843 | -0.648646329 |
| homeostatic | 9dpa | 199.688337 | 249.6005861 | 224.6444616 | 0.321703325 |
| homeostatic | 9dpa | 539.0375008 | 598.1281194 | 568.5828101 | 0.153125781 |
| homeostatic | 9dpa | 11.72595709 | 79.05612466 | 45.39104088 | 2.750308096 |
| homeostatic | 9dpa | 415.5586208 | 338.197952 | 376.8782864 | -0.297484492 |
| homeostatic | 9dpa | 7.765361155 | 35.40608569 | 21.58572342 | 2.191136005 |
| homeostatic | 9dpa | 214.0736375 | 283.3946991 | 248.7341683 | 0.404487882 |
| homeostatic | 9dpa | 128.8413008 | 82.02191453 | 105.4316077 | -0.654793532 |
| homeostatic | 9dpa | 72.95118128 | 24.13918334 | 48.54518231 | -1.591029826 |
| homeostatic | 9dpa | 4983.761044 | 5801.754341 | 5392.757693 | 0.219079418 |

| | | | | | |
|---|---|---|---|---|---|
| homeostatic | 9dpa | 8.881061811 | 18.34323696 | 13.61214938 | 1.041538185 |
| homeostatic | 9dpa | 267.3952485 | 218.6165001 | 243.0058743 | -0.288533469 |
| homeostatic | 9dpa | 25.25515184 | 64.15949117 | 44.7073215 | 1.341740112 |
| homeostatic | 9dpa | 1099.250608 | 1012.062053 | 1055.656331 | -0.118015282 |
| homeostatic | 9dpa | 44.83679647 | 165.783825 | 105.3103108 | 1.885912649 |
| homeostatic | 9dpa | 145.6306276 | 42.50937888 | 94.07000325 | -1.776054155 |
| homeostatic | 9dpa | 90.55678742 | 58.68416942 | 74.62047842 | -0.625292658 |
| homeostatic | 9dpa | 81.08761128 | 64.225193 | 72.65640214 | -0.33148054 |
| homeostatic | 9dpa | 127.0976508 | 108.7290394 | 117.9133451 | -0.224307672 |
| homeostatic | 9dpa | 140.2582325 | 161.5549362 | 150.9065843 | 0.199794577 |
| homeostatic | 9dpa | 23.40792991 | 36.3815162 | 29.89472306 | 0.624128034 |
| homeostatic | 9dpa | 767.8850821 | 832.6587526 | 800.2719174 | 0.117818785 |
| homeostatic | 9dpa | 74.0678959 | 61.57289566 | 67.82039578 | -0.262932667 |
| homeostatic | 9dpa | 41.04616277 | 31.5780127 | 36.31208774 | -0.382211904 |
| homeostatic | 9dpa | 25307.68707 | 20304.65384 | 22806.17046 | -0.317774717 |
| homeostatic | 9dpa | 44.45404975 | 13.72097835 | 29.08751405 | -1.69993403 |
| homeostatic | 9dpa | 21.38990646 | 30.76600222 | 26.07795434 | 0.541567164 |
| homeostatic | 9dpa | 27.41462971 | 8.871477809 | 18.14305376 | -1.621647098 |
| homeostatic | 9dpa | 71.82554878 | 54.93612358 | 63.38083618 | -0.385311723 |
| homeostatic | 9dpa | 846.1352853 | 1121.385329 | 983.7603069 | 0.406514104 |
| homeostatic | 9dpa | 68.46521305 | 85.14279977 | 76.80400641 | 0.316092152 |
| homeostatic | 9dpa | 95.63203634 | 75.07300973 | 85.35252303 | -0.351611327 |
| homeostatic | 9dpa | 33.60144083 | 47.91983914 | 40.76063998 | 0.507670863 |
| homeostatic | 9dpa | 1065.585797 | 1204.059982 | 1134.82289 | 0.176151701 |
| homeostatic | 9dpa | 388.6158863 | 423.0886082 | 405.8522472 | 0.122266328 |
| homeostatic | 9dpa | 125.6399443 | 144.5994033 | 135.1196738 | 0.205068193 |
| homeostatic | 9dpa | 190.4646255 | 173.942607 | 182.2036162 | -0.141926228 |
| homeostatic | 9dpa | 1096.788198 | 1183.53091 | 1140.159554 | 0.110936715 |
| homeostatic | 9dpa | 756.0343514 | 658.6583933 | 707.3463724 | -0.196775306 |
| homeostatic | 9dpa | 197.3571461 | 358.124532 | 277.740839 | 0.860270731 |
| homeostatic | 9dpa | 2317.685012 | 2082.064992 | 2199.875002 | -0.154083613 |
| homeostatic | 9dpa | 26.37362369 | 43.26768548 | 34.82065458 | 0.71438067 |
| homeostatic | 9dpa | 33.31258422 | 78.50623284 | 55.90940853 | 1.237487572 |
| homeostatic | 9dpa | 33.72099858 | 4.675064563 | 19.19803157 | -2.836058339 |
| homeostatic | 9dpa | 303.8186546 | 260.5487307 | 282.1836927 | -0.223745544 |
| homeostatic | 9dpa | 618.7259728 | 680.713549 | 649.7197609 | 0.135729017 |
| homeostatic | 9dpa | 62.29294908 | 36.56514503 | 49.42904706 | -0.769703152 |
| homeostatic | 9dpa | 251.747849 | 280.563526 | 266.1556875 | 0.163017428 |
| homeostatic | 9dpa | 129.4090009 | 25.59002064 | 77.49951077 | -2.340579993 |
| homeostatic | 9dpa | 30.40879314 | 9.59174234 | 20.00026774 | -1.659135084 |
| homeostatic | 9dpa | 1601.578152 | 1707.918989 | 1654.748571 | 0.09140335 |
| homeostatic | 9dpa | 555.8871273 | 613.5259145 | 584.7065209 | 0.143321487 |
| homeostatic | 9dpa | 61.27933329 | 80.4579195 | 70.86862639 | 0.393554428 |
| homeostatic | 9dpa | 196.2236874 | 222.971756 | 209.5977217 | 0.183578084 |
| homeostatic | 9dpa | 2.503923346 | 30.88367856 | 16.69380096 | 3.6282322 |

| | | | | | |
|---|---|---|---|---|---|
| homeostatic | 9dpa | 2.503923346 | 30.88367856 | 16.69380096 | 3.6282322 |
| homeostatic | 9dpa | 176.4637121 | 141.2413768 | 158.8525444 | -0.321563609 |
| homeostatic | 9dpa | 195.610874 | 251.1400193 | 223.3754467 | 0.359430962 |
| homeostatic | 9dpa | 104.7789847 | 56.59853146 | 80.68875808 | -0.887982706 |
| homeostatic | 9dpa | 1363.109005 | 1840.858817 | 1601.983911 | 0.433214254 |
| homeostatic | 9dpa | 9.190479633 | 22.78718583 | 15.98883273 | 1.308949274 |
| homeostatic | 9dpa | 39.04501711 | 72.78148901 | 55.91325306 | 0.895829263 |
| homeostatic | 9dpa | 79.71237309 | 62.50511793 | 71.10874551 | -0.347622726 |
| homeostatic | 9dpa | 156.6372932 | 112.3049967 | 134.471145 | -0.474558837 |
| homeostatic | 9dpa | 17104.99062 | 18142.76493 | 17623.87777 | 0.085156978 |
| homeostatic | 9dpa | 30.06194108 | 105.579391 | 67.82066602 | 1.811884879 |
| homeostatic | 9dpa | 78.31276852 | 16.8377426 | 47.57525556 | -2.215686664 |
| homeostatic | 9dpa | 1090.029754 | 958.478093 | 1024.253923 | -0.185134917 |
| homeostatic | 9dpa | 109.9133629 | 75.51792131 | 92.71564213 | -0.541170033 |
| homeostatic | 9dpa | 34.68878498 | 80.21112145 | 57.44995321 | 1.208772421 |
| homeostatic | 9dpa | 41.59604739 | 18.31272286 | 29.95438512 | -1.173581503 |
| homeostatic | 9dpa | 35.26695387 | 23.74535362 | 29.50615374 | -0.564140517 |
| homeostatic | 9dpa | 151.4467508 | 190.6789689 | 171.0628598 | 0.338234148 |
| homeostatic | 9dpa | 151.4467508 | 190.6789689 | 171.0628598 | 0.338234148 |
| homeostatic | 9dpa | 621.4109977 | 674.2597578 | 647.8353777 | 0.121359489 |
| homeostatic | 9dpa | 41.83688072 | 31.22674718 | 36.53181395 | -0.415488792 |
| homeostatic | 9dpa | 14279.84904 | 15218.3767 | 14749.11287 | 0.091871765 |
| homeostatic | 9dpa | 56.55847991 | 124.8430804 | 90.70078013 | 1.142378803 |
| homeostatic | 9dpa | 495.7842269 | 360.3322235 | 428.0582252 | -0.46112784 |
| homeostatic | 9dpa | 251.2213131 | 338.4387134 | 294.8300132 | 0.430094813 |
| homeostatic | 9dpa | 112425.7521 | 127834.6155 | 120130.1838 | 0.185302818 |
| homeostatic | 9dpa | 28.1343391 | 86.91146278 | 57.52290094 | 1.62573815 |
| homeostatic | 9dpa | 94.83473549 | 111.6847342 | 103.2597348 | 0.239184366 |
| homeostatic | 9dpa | 75.30414224 | 60.01926182 | 67.66170203 | -0.332872999 |
| homeostatic | 9dpa | 61.15170578 | 81.09222639 | 71.12196609 | 0.410145166 |
| homeostatic | 9dpa | 934.4581683 | 734.5220611 | 834.4901147 | -0.347959893 |
| homeostatic | 9dpa | 81.58020891 | 61.59555392 | 71.58788142 | -0.407662967 |
| homeostatic | 9dpa | 861.1197783 | 923.4230304 | 892.2714044 | 0.103383029 |
| homeostatic | 9dpa | 2909.137331 | 3563.909787 | 3236.523559 | 0.293064056 |
| homeostatic | 9dpa | 30.29599861 | 43.34144388 | 36.81872125 | 0.505419001 |
| homeostatic | 9dpa | 29.2498811 | 18.6497805 | 23.9498308 | -0.652811702 |
| homeostatic | 9dpa | 81.98106787 | 116.1177562 | 99.04941206 | 0.496682778 |
| homeostatic | 9dpa | 250.8372806 | 220.3928914 | 235.615086 | -0.188477234 |
| homeostatic | 9dpa | 53.55784843 | 75.41294935 | 64.48539889 | 0.496711105 |
| homeostatic | 9dpa | 1193.198208 | 1116.19136 | 1154.694784 | -0.097057104 |
| homeostatic | 9dpa | 55.51750907 | 39.03864211 | 47.27807559 | -0.516822125 |
| homeostatic | 9dpa | 61.05253721 | 5.197311876 | 33.12492454 | -3.553963957 |
| homeostatic | 9dpa | 48.39128768 | 6.852843461 | 27.62206557 | -2.822172472 |
| homeostatic | 9dpa | 90.74124972 | 171.7034984 | 131.2223741 | 0.91998259 |
| homeostatic | 9dpa | 229.53959 | 296.7066607 | 263.1231253 | 0.372465761 |

| | | | | | |
|---|---|---|---|---|---|
| homeostatic | 9dpa | 26.22236959 | 7.560524436 | 16.89144701 | -1.78554492 |
| homeostatic | 9dpa | 38.5647323 | 28.27519604 | 33.41996417 | -0.454452795 |
| homeostatic | 9dpa | 94.41879107 | 192.6853725 | 143.5520818 | 1.029055137 |
| homeostatic | 9dpa | 29.7586015 | 14.79865375 | 22.27862762 | -1.002137837 |
| homeostatic | 9dpa | 42.94261692 | 28.62351462 | 35.78306577 | -0.596169368 |
| homeostatic | 9dpa | 17.11259464 | 33.80353164 | 25.45806314 | 0.982000783 |
| homeostatic | 9dpa | 61.37831499 | 47.2878555 | 54.33308524 | -0.384768741 |
| homeostatic | 9dpa | 420.1678444 | 514.3186635 | 467.2432539 | 0.293453346 |
| homeostatic | 9dpa | 223.8174348 | 176.0067609 | 199.9120978 | -0.351212937 |
| homeostatic | 9dpa | 8.34346947 | 57.00560902 | 32.67453925 | 2.767969222 |
| homeostatic | 9dpa | 4000.247331 | 2843.289587 | 3421.768459 | -0.492580152 |
| homeostatic | 9dpa | 307.6501974 | 197.1378355 | 252.3940165 | -0.643098296 |
| homeostatic | 9dpa | 106.9289051 | 250.5048233 | 178.7168642 | 1.228493728 |
| homeostatic | 9dpa | 52871.25358 | 59898.07783 | 56384.66571 | 0.180024484 |
| homeostatic | 9dpa | 79.44003269 | 44.40351184 | 61.92177226 | -0.84364185 |
| homeostatic | 9dpa | 753.6027773 | 699.7916661 | 726.6972217 | -0.111417696 |
| homeostatic | 9dpa | 141.5526117 | 119.2283062 | 130.390459 | -0.247462181 |
| homeostatic | 9dpa | 29.23743475 | 41.2539323 | 35.24568352 | 0.496552757 |
| homeostatic | 9dpa | 63.66132032 | 54.71266131 | 59.18699082 | -0.216833233 |
| homeostatic | 9dpa | 44.91220145 | 99.11466255 | 72.013432 | 1.143614631 |
| homeostatic | 9dpa | 152.5776568 | 105.7131669 | 129.1454119 | -0.528317757 |
| homeostatic | 9dpa | 10.44558907 | 34.67020471 | 22.55789689 | 1.727964945 |
| homeostatic | 9dpa | 616.4586519 | 205.0955362 | 410.777094 | -1.587770697 |
| homeostatic | 9dpa | 73.43642722 | 91.39569192 | 82.41605957 | 0.319910921 |
| homeostatic | 9dpa | 27.53064852 | 34.47249486 | 31.00157169 | 0.314951049 |
| homeostatic | 9dpa | 169.0710021 | 218.6028094 | 193.8369057 | 0.368597264 |
| homeostatic | 9dpa | 236.946907 | 149.8156396 | 193.3812733 | -0.658290644 |
| homeostatic | 9dpa | 1544.922611 | 1290.567275 | 1417.744943 | -0.258366353 |
| homeostatic | 9dpa | 22.99148753 | 36.08360496 | 29.53754624 | 0.648461731 |
| homeostatic | 9dpa | 42.3744663 | 101.5135658 | 71.94401604 | 1.260886729 |
| homeostatic | 9dpa | 227.3849559 | 212.4581121 | 219.921534 | -0.097716824 |
| homeostatic | 9dpa | 10.1724321 | 45.46850084 | 27.82046647 | 2.158480944 |
| homeostatic | 9dpa | 118.3714827 | 159.5959205 | 138.9837016 | 0.428527132 |
| homeostatic | 9dpa | 61.91910116 | 48.4297882 | 55.17444468 | -0.35497382 |
| homeostatic | 9dpa | 41.18047761 | 61.37690917 | 51.27869339 | 0.576190408 |
| homeostatic | 9dpa | 49.74672358 | 28.59232184 | 39.16952271 | -0.798987471 |
| homeostatic | 9dpa | 41.18894442 | 27.05027837 | 34.11961139 | -0.617250761 |
| homeostatic | 9dpa | 92.74146308 | 82.34731796 | 87.54439052 | -0.17169821 |
| homeostatic | 9dpa | 238.2108404 | 310.5220441 | 274.3664423 | 0.383145102 |
| homeostatic | 9dpa | 73.23559026 | 109.3902371 | 91.31291368 | 0.578825601 |
| homeostatic | 9dpa | 21.10291082 | 63.96281705 | 42.53286393 | 1.601862999 |
| homeostatic | 9dpa | 68.458085 | 55.45251819 | 61.95530159 | -0.294348725 |
| homeostatic | 9dpa | 214.218003 | 234.1051362 | 224.1615696 | 0.12680542 |
| homeostatic | 9dpa | 76.39383026 | 22.61403963 | 49.50393494 | -1.75305588 |
| homeostatic | 9dpa | 7416.056795 | 5406.55047 | 6411.303632 | -0.455963344 |

| | | | | | |
|---|---|---|---|---|---|
| homeostatic | 9dpa | 323.9603576 | 359.5353733 | 341.7478654 | 0.14922829 |
| homeostatic | 9dpa | 73.04083671 | 116.2347842 | 94.63781043 | 0.667973459 |
| homeostatic | 9dpa | 399.4554944 | 423.1609306 | 411.3082125 | 0.089721674 |
| homeostatic | 9dpa | 117.2691408 | 48.47516485 | 82.87215281 | -1.27286984 |
| homeostatic | 9dpa | 51.11161652 | 30.40659399 | 40.75910525 | -0.746472335 |
| homeostatic | 9dpa | 75.45358224 | 44.13126504 | 59.79242364 | -0.772523609 |
| homeostatic | 9dpa | 269.960515 | 359.9128137 | 314.9366644 | 0.413158725 |
| homeostatic | 9dpa | 76.43056811 | 90.31873922 | 83.37465366 | 0.250667378 |
| homeostatic | 9dpa | 46.93721554 | 59.28170062 | 53.10945808 | 0.33228805 |
| homeostatic | 9dpa | 1139.830455 | 1011.701506 | 1075.76598 | -0.171979599 |
| homeostatic | 9dpa | 31.58124805 | 20.33880565 | 25.96002685 | -0.610289694 |
| homeostatic | 9dpa | 945.0701192 | 1092.87571 | 1018.972914 | 0.208340137 |
| homeostatic | 9dpa | 58.43092097 | 49.12750779 | 53.77921438 | -0.267129434 |
| homeostatic | 9dpa | 6.207666045 | 27.61317231 | 16.91041918 | 2.15131819 |
| homeostatic | 9dpa | 303.0032588 | 408.2426976 | 355.6229782 | 0.428367528 |
| homeostatic | 9dpa | 199.9778417 | 124.9197641 | 162.4488029 | -0.677244884 |
| homeostatic | 9dpa | 221.9589782 | 30.96470009 | 126.4618391 | -2.841977419 |
| homeostatic | 9dpa | 65.38026885 | 43.64097282 | 54.51062083 | -0.580899527 |
| homeostatic | 9dpa | 59.92143864 | 9.016195943 | 34.46881729 | -2.724495447 |
| homeostatic | 9dpa | 109.6012219 | 124.569412 | 117.0853169 | 0.191273066 |
| homeostatic | 9dpa | 618.6109417 | 541.6175242 | 580.1142329 | -0.192499219 |
| homeostatic | 9dpa | 14.07467853 | 45.32170957 | 29.69819405 | 1.68632988 |
| homeostatic | 9dpa | 15.29296241 | 50.02118264 | 32.65707252 | 1.710488726 |
| homeostatic | 9dpa | 2016.742839 | 2090.623124 | 2053.682981 | 0.052888528 |
| homeostatic | 9dpa | 209.3925215 | 249.5994395 | 229.4959805 | 0.252602749 |
| homeostatic | 9dpa | 157.0021406 | 191.1039101 | 174.0530253 | 0.286682782 |
| homeostatic | 9dpa | 281.5536128 | 175.7878663 | 228.6707395 | -0.679658196 |
| homeostatic | 9dpa | 63.35241375 | 89.04684028 | 76.19962702 | 0.48414768 |
| homeostatic | 9dpa | 107.4394339 | 94.55616519 | 100.9977995 | -0.192382197 |
| homeostatic | 9dpa | 36.30536227 | 28.9180164 | 32.61168933 | -0.313796979 |
| homeostatic | 9dpa | 167.8822785 | 118.3956203 | 143.1389494 | -0.501386404 |
| homeostatic | 9dpa | 75.09171046 | 16.03886821 | 45.56528933 | -2.228602481 |
| homeostatic | 9dpa | 16.36936851 | 111.8525006 | 64.11093455 | 2.772634343 |
| homeostatic | 9dpa | 920.7385495 | 821.0276597 | 870.8831046 | -0.167359246 |
| homeostatic | 9dpa | 36.68152222 | 27.26603744 | 31.97377983 | -0.439202338 |
| homeostatic | 9dpa | 39.41840895 | 27.31211213 | 33.36526054 | -0.546978845 |
| homeostatic | 9dpa | 14.43194719 | 171.1714289 | 92.80168803 | 3.56670654 |
| homeostatic | 9dpa | 4151.448375 | 3730.078526 | 3940.763451 | -0.154205102 |
| homeostatic | 9dpa | 36.16778167 | 240.4091093 | 138.2884455 | 2.73303149 |
| homeostatic | 9dpa | 80.74032261 | 40.40544924 | 60.57288592 | -0.995419441 |
| homeostatic | 9dpa | 48.24883625 | 71.63457541 | 59.94170583 | 0.576173546 |
| homeostatic | 9dpa | 63.09803121 | 43.41081576 | 53.25442348 | -0.531670472 |
| homeostatic | 9dpa | 98.94520497 | 21.9117839 | 60.42849443 | -2.172810196 |
| homeostatic | 9dpa | 83.77519549 | 61.02083985 | 72.39801767 | -0.467344539 |
| homeostatic | 9dpa | 40.47451806 | 30.87476549 | 35.67464178 | -0.395407393 |

| | | | | | |
|---|---|---|---|---|---|
| homeostatic | 9dpa | 103.4812118 | 149.7728734 | 126.6270426 | 0.533204031 |
| homeostatic | 9dpa | 110.9506994 | 133.7658713 | 122.3582854 | 0.268063619 |
| homeostatic | 9dpa | 188.6455559 | 25.12709269 | 106.8863243 | -2.908832552 |
| homeostatic | 9dpa | 71.43936575 | 6.142277671 | 38.79082171 | -3.539304563 |
| homeostatic | 9dpa | 33.18492668 | 21.28828853 | 27.23660761 | -0.631880912 |
| homeostatic | 9dpa | 39.24515792 | 63.62241201 | 51.43378496 | 0.697408198 |
| homeostatic | 9dpa | 62.15005846 | 29.40685716 | 45.77845781 | -1.081172454 |
| homeostatic | 9dpa | 47.99878084 | 61.51460067 | 54.75669076 | 0.366578445 |
| homeostatic | 9dpa | 63.6083265 | 9.350129126 | 36.47922781 | -2.75858003 |
| homeostatic | 9dpa | 109.0702765 | 88.21684948 | 98.643563 | -0.312871349 |
| homeostatic | 9dpa | 6.600799639 | 31.35000594 | 18.97540279 | 2.248067403 |
| homeostatic | 9dpa | 150.1120638 | 170.1396536 | 160.1258587 | 0.180683435 |
| homeostatic | 9dpa | 165.1792163 | 148.3197553 | 156.7494858 | -0.149785199 |
| homeostatic | 9dpa | 90.60533073 | 65.35914084 | 77.98223579 | -0.47117544 |
| homeostatic | 9dpa | 43.02087022 | 26.3102751 | 34.66557266 | -0.71857635 |
| homeostatic | 9dpa | 18.59347306 | 57.95327023 | 38.27337164 | 1.641652635 |
| homeostatic | 9dpa | 384.6098623 | 433.9841482 | 409.2970053 | 0.171490417 |
| homeostatic | 9dpa | 65.13671372 | 47.77783059 | 56.45727216 | -0.452722968 |
| homeostatic | 9dpa | 50.1830704 | 30.78093392 | 40.48200216 | -0.707468528 |
| homeostatic | 9dpa | 96.25156909 | 61.5145635 | 78.88306629 | -0.65288639 |
| homeostatic | 9dpa | 142.9097445 | 159.7665127 | 151.3381286 | 0.166800423 |
| homeostatic | 9dpa | 27.67908174 | 47.15315142 | 37.41611658 | 0.76515189 |
| homeostatic | 9dpa | 1016.536401 | 953.4619481 | 984.9991743 | -0.090826691 |
| homeostatic | 9dpa | 402.8686572 | 437.5559534 | 420.2123053 | 0.119448545 |
| homeostatic | 9dpa | 316.7480494 | 291.4463911 | 304.0972203 | -0.115855522 |
| homeostatic | 9dpa | 101.8911499 | 90.8710075 | 96.38107871 | -0.175212041 |
| homeostatic | 9dpa | 43.70141422 | 35.86605676 | 39.78373549 | -0.275282205 |
| homeostatic | 9dpa | 206.3452724 | 167.6462016 | 186.995737 | -0.302452536 |
| homeostatic | 9dpa | 1853.096012 | 1961.744558 | 1907.420285 | 0.084075925 |
| homeostatic | 9dpa | 65.2236673 | 46.04450146 | 55.63408438 | -0.501619452 |
| homeostatic | 9dpa | 388.3723069 | 279.8724192 | 334.1223631 | -0.473894248 |
| homeostatic | 9dpa | 47.4332355 | 38.26427419 | 42.84875484 | -0.303783901 |
| homeostatic | 9dpa | 33.22421528 | 50.98506573 | 42.10464051 | 0.605961719 |
| homeostatic | 9dpa | 554.3481208 | 513.7699437 | 534.0590322 | -0.109932937 |
| homeostatic | 9dpa | 409.4014314 | 371.3312709 | 390.3663512 | -0.140470537 |
| homeostatic | 9dpa | 92.48797763 | 126.8374613 | 109.6627195 | 0.453281265 |
| homeostatic | 9dpa | 42.82020674 | 18.4399228 | 30.63006477 | -1.214632814 |
| homeostatic | 9dpa | 39.48199535 | 27.49058537 | 33.48629036 | -0.528873182 |
| homeostatic | 9dpa | 28.52372452 | 46.25212475 | 37.38792463 | 0.694163505 |
| homeostatic | 9dpa | 49.42185362 | 60.2486461 | 54.83524986 | 0.283277884 |
| homeostatic | 9dpa | 40.73402322 | 51.77092841 | 46.25247581 | 0.342038879 |
| homeostatic | 9dpa | 85.44155505 | 27.78940324 | 56.61547915 | -1.617791429 |
| homeostatic | 9dpa | 1494.045205 | 1098.45499 | 1296.250097 | -0.444477718 |
| homeostatic | 9dpa | 2006.554604 | 1877.464312 | 1942.009458 | -0.096775543 |
| homeostatic | 9dpa | 91.66513462 | 64.63380675 | 78.14947068 | -0.505202887 |

| | | | | | |
|---|---|---|---|---|---|
| homeostatic | 9dpa | 55.42347425 | 24.67452044 | 40.04899735 | -1.16172567 |
| homeostatic | 9dpa | 20610.48453 | 17026.3454 | 18818.41496 | -0.275648503 |
| homeostatic | 9dpa | 8.568968645 | 37.22439469 | 22.89668167 | 2.112456956 |
| homeostatic | 9dpa | 50.93108339 | 147.7409143 | 99.33599884 | 1.53672688 |
| homeostatic | 9dpa | 312.4978622 | 363.9199695 | 338.2089159 | 0.223962011 |
| homeostatic | 9dpa | 17.33456687 | 1.417448693 | 9.376007783 | -3.611417675 |
| homeostatic | 9dpa | 28.48744742 | 73.20621563 | 50.84683153 | 1.360849837 |
| homeostatic | 9dpa | 35.74850326 | 28.78777674 | 32.26814 | -0.303877461 |
| homeostatic | 9dpa | 316.5597467 | 140.6555937 | 228.6076702 | -1.169957555 |
| homeostatic | 9dpa | 157.8438305 | 142.7284763 | 150.2861534 | -0.136262221 |
| homeostatic | 9dpa | 87.72035806 | 53.00582218 | 70.36309012 | -0.721103939 |
| homeostatic | 9dpa | 332.0572575 | 299.5088999 | 315.7830787 | -0.151030534 |
| homeostatic | 9dpa | 56.21331094 | 16.65455241 | 36.43393168 | -1.755923305 |
| homeostatic | 9dpa | 247.5054455 | 218.1163601 | 232.8109028 | -0.179246328 |
| homeostatic | 9dpa | 134.6748907 | 108.7221282 | 121.6985094 | -0.306317174 |
| homeostatic | 9dpa | 36.68884985 | 11.78415092 | 24.23650038 | -1.637878891 |
| homeostatic | 9dpa | 78.82716093 | 65.42876849 | 72.12796471 | -0.261636552 |
| homeostatic | 9dpa | 390.8958127 | 343.6168897 | 367.2563512 | -0.185801683 |
| homeostatic | 9dpa | 218.3033256 | 95.02403525 | 156.6636804 | -1.198777609 |
| homeostatic | 9dpa | 54.46529849 | 64.97767543 | 59.72148696 | 0.248450371 |
| homeostatic | 9dpa | 426.1395637 | 490.5758062 | 458.3576849 | 0.204556345 |
| homeostatic | 9dpa | 323.8687953 | 261.5247545 | 292.6967749 | -0.308207055 |
| homeostatic | 9dpa | 386.2944907 | 597.8183771 | 492.0564339 | 0.628899035 |
| homeostatic | 9dpa | 131.2916475 | 75.40770122 | 103.3496743 | -0.803256798 |
| homeostatic | 9dpa | 340.0170891 | 390.1666345 | 365.0918618 | 0.202923479 |
| homeostatic | 9dpa | 234.5270712 | 217.5321753 | 226.0296232 | -0.112644364 |
| homeostatic | 9dpa | 142.7751598 | 165.1348262 | 153.954993 | 0.205307451 |
| homeostatic | 9dpa | 865.3247969 | 800.7603135 | 833.0425552 | -0.10866861 |
| homeostatic | 9dpa | 20.15473101 | 36.82414817 | 28.48943959 | 0.865205343 |
| homeostatic | 9dpa | 29.52715196 | 8.734803078 | 19.13097752 | -1.761187886 |
| homeostatic | 9dpa | 23.51939099 | 37.93605126 | 30.72772112 | 0.678791997 |
| homeostatic | 9dpa | 5.196624924 | 35.54127501 | 20.36894997 | 2.772787068 |
| homeostatic | 9dpa | 248.4013476 | 282.6081234 | 265.5047355 | 0.191031663 |
| homeostatic | 9dpa | 34.25208775 | 49.3988865 | 41.82548712 | 0.531916936 |
| homeostatic | 9dpa | 5.411980197 | 36.85272009 | 21.13235014 | 2.760898277 |
| homeostatic | 9dpa | 22.97213927 | 51.88729769 | 37.42971848 | 1.173037482 |
| homeostatic | 9dpa | 50.84087032 | 37.15298402 | 43.99692717 | -0.466045913 |
| homeostatic | 9dpa | 534.7812454 | 601.524358 | 568.1528017 | 0.173074302 |
| homeostatic | 9dpa | 104.095881 | 88.58903643 | 96.34245871 | -0.234661897 |
| homeostatic | 9dpa | 75.28894202 | 64.19663509 | 69.74278855 | -0.238182482 |
| homeostatic | 9dpa | 94.22374419 | 64.589999 | 79.40687159 | -0.538751992 |
| homeostatic | 9dpa | 105.7171992 | 157.5522115 | 131.6347054 | 0.57556397 |
| homeostatic | 9dpa | 156.7801183 | 121.1993921 | 138.9897552 | -0.37548413 |
| homeostatic | 9dpa | 204.9415788 | 276.6854621 | 240.8135204 | 0.433977976 |
| homeostatic | 9dpa | 98.27528592 | 118.4995895 | 108.3874377 | 0.278447741 |

| | | | | | |
|---|---|---|---|---|---|
| homeostatic | 9dpa | 1492.196197 | 1172.397641 | 1332.296919 | -0.347954758 |
| homeostatic | 9dpa | 59.18957026 | 25.06862036 | 42.12909531 | -1.234388725 |
| homeostatic | 9dpa | 860.3133583 | 898.2893959 | 879.3013771 | 0.065250457 |
| homeostatic | 9dpa | 92.83643085 | 114.7325986 | 103.7845147 | 0.295488722 |
| homeostatic | 9dpa | 29.40733635 | 18.38500491 | 23.89617063 | -0.662833584 |
| homeostatic | 9dpa | 62.25889654 | 13.60814458 | 37.93352056 | -2.194559334 |
| homeostatic | 9dpa | 45.92616194 | 10.35192868 | 28.13904531 | -2.138173582 |
| homeostatic | 9dpa | 31.57754626 | 17.7707883 | 24.67416728 | -0.827199685 |
| homeostatic | 9dpa | 355.3075695 | 427.5206503 | 391.4141099 | 0.264326499 |
| homeostatic | 9dpa | 68.96173966 | 94.97137805 | 81.96655885 | 0.46528843 |
| homeostatic | 9dpa | 63.65017818 | 55.23428918 | 59.44223368 | -0.210601142 |
| homeostatic | 9dpa | 377.0162517 | 308.098456 | 342.5573538 | -0.289105446 |
| homeostatic | 9dpa | 396.7795311 | 361.3480756 | 379.0638033 | -0.133693407 |
| homeostatic | 9dpa | 45.44950408 | 66.62866434 | 56.03908421 | 0.545736674 |
| homeostatic | 9dpa | 1638.415684 | 2063.173195 | 1850.79444 | 0.33229104 |
| homeostatic | 9dpa | 263.3940239 | 208.873278 | 236.133651 | -0.333781428 |
| homeostatic | 9dpa | 1088.681297 | 1018.399642 | 1053.54047 | -0.098150698 |
| homeostatic | 9dpa | 180.0468166 | 207.5787933 | 193.812805 | 0.203649266 |
| homeostatic | 9dpa | 844.2631501 | 1038.754759 | 941.5089543 | 0.300575728 |
| homeostatic | 9dpa | 18.86940145 | 30.30410339 | 24.58675242 | 0.675689261 |
| homeostatic | 9dpa | 60.79372735 | 91.74922887 | 76.27147811 | 0.595706913 |
| homeostatic | 9dpa | 137.9004488 | 53.41745219 | 95.65895051 | -1.369893828 |
| homeostatic | 9dpa | 263.8720369 | 293.9348139 | 278.9034254 | 0.15897072 |
| homeostatic | 9dpa | 62.3943903 | 75.02017205 | 68.70728117 | 0.25909944 |
| homeostatic | 9dpa | 125.2308154 | 54.78848486 | 90.00965014 | -1.192124605 |
| homeostatic | 9dpa | 38.56810364 | 14.85662113 | 26.71236239 | -1.384205647 |
| homeostatic | 9dpa | 175.6554098 | 150.0557755 | 162.8555927 | -0.219293489 |
| homeostatic | 9dpa | 200.6174113 | 87.33952151 | 143.9784664 | -1.199014984 |
| homeostatic | 9dpa | 160.7021169 | 179.5989685 | 170.1505427 | 0.169759282 |
| homeostatic | 9dpa | 282.6377039 | 237.0264178 | 259.8320609 | -0.251994809 |
| homeostatic | 9dpa | 1152.263735 | 1057.07409 | 1104.668912 | -0.126040358 |
| homeostatic | 9dpa | 67.45949023 | 56.33620175 | 61.89784599 | -0.268627453 |
| homeostatic | 9dpa | 14.4682595 | 34.48587153 | 24.47706551 | 1.252084281 |
| homeostatic | 9dpa | 14.72249032 | 26.10155426 | 20.41202229 | 0.834731633 |
| homeostatic | 9dpa | 37.84279012 | 23.08121714 | 30.46200363 | -0.718359741 |
| homeostatic | 9dpa | 155.9891919 | 82.76944653 | 119.3793192 | -0.912644094 |
| homeostatic | 9dpa | 279.5498995 | 323.5231075 | 301.5365035 | 0.209477828 |
| homeostatic | 9dpa | 249.2914142 | 103.299401 | 176.2954076 | -1.270658425 |
| homeostatic | 9dpa | 190.274754 | 234.9128618 | 212.5938079 | 0.304636399 |
| homeostatic | 9dpa | 86.04878458 | 56.32652072 | 71.18765265 | -0.608649038 |
| homeostatic | 9dpa | 203.7588706 | 85.85328612 | 144.8060783 | -1.248487381 |
| homeostatic | 9dpa | 12.74440372 | 23.63569124 | 18.19004748 | 0.895873856 |
| homeostatic | 9dpa | 446.8013271 | 416.0940097 | 431.4476684 | -0.099623652 |
| homeostatic | 9dpa | 47.6406816 | 33.60536803 | 40.62302482 | -0.520634869 |
| homeostatic | 9dpa | 1222.399026 | 1078.894912 | 1150.646969 | -0.181607702 |

| | | | | | |
|---|---|---|---|---|---|
| homeostatic | 9dpa | 10.57212079 | 46.07347441 | 28.3227976 | 2.125548856 |
| homeostatic | 9dpa | 186.9874909 | 229.1020379 | 208.0447644 | 0.291708555 |
| homeostatic | 9dpa | 66.46402317 | 108.1729016 | 87.31846238 | 0.700092473 |
| homeostatic | 9dpa | 85.38728664 | 96.15859362 | 90.77294013 | 0.17257443 |
| homeostatic | 9dpa | 645.8491403 | 419.1600027 | 532.5045715 | -0.624551261 |
| homeostatic | 9dpa | 153.5867224 | 136.7185295 | 145.1526259 | -0.174441049 |
| homeostatic | 9dpa | 158.4059649 | 181.8725381 | 170.1392515 | 0.196365451 |
| homeostatic | 9dpa | 649.9489675 | 523.9795298 | 586.9642486 | -0.309782181 |
| homeostatic | 9dpa | 151.2121447 | 185.7733345 | 168.4927396 | 0.301340023 |
| homeostatic | 9dpa | 61.59545239 | 49.40984953 | 55.50265096 | -0.314730742 |
| homeostatic | 9dpa | 26.64241632 | 83.97458606 | 55.30850119 | 1.656712975 |
| homeostatic | 9dpa | 28.96551699 | 18.65428924 | 23.80990311 | -0.638116103 |
| homeostatic | 9dpa | 37.40514811 | 46.41450465 | 41.90982638 | 0.329226874 |
| homeostatic | 9dpa | 209.1054438 | 188.3233162 | 198.71438 | -0.156922265 |
| homeostatic | 9dpa | 67.78379796 | 26.03068407 | 46.90724101 | -1.373400462 |
| homeostatic | 9dpa | 112.9153095 | 153.826694 | 133.3710018 | 0.444884798 |
| homeostatic | 9dpa | 55.72455991 | 67.4117207 | 61.56814031 | 0.261372424 |
| homeostatic | 9dpa | 66.20892433 | 52.21811959 | 59.21352196 | -0.342807242 |
| homeostatic | 9dpa | 45.81541111 | 10.03054086 | 27.92297599 | -2.197158546 |
| homeostatic | 9dpa | 218.9387324 | 134.17693 | 176.5578312 | -0.709730807 |
| homeostatic | 9dpa | 21.10616723 | 31.91999976 | 26.51308349 | 0.60461986 |
| homeostatic | 9dpa | 89.38676054 | 28.07393964 | 58.73035009 | -1.674832293 |
| homeostatic | 9dpa | 71.69945943 | 37.12902156 | 54.4142405 | -0.956677943 |
| homeostatic | 9dpa | 495.269536 | 560.8654632 | 528.0674996 | 0.178603678 |
| homeostatic | 9dpa | 195.94109 | 221.3716918 | 208.6563909 | 0.182627441 |
| homeostatic | 9dpa | 48.1585247 | 65.65410661 | 56.90631566 | 0.450642092 |
| homeostatic | 9dpa | 316.2888482 | 75.95364205 | 196.1212451 | -2.058276093 |
| homeostatic | 9dpa | 45.31084905 | 59.8123021 | 52.56157558 | 0.394299468 |
| homeostatic | 9dpa | 124.335059 | 67.68523949 | 96.01014927 | -0.880738887 |
| homeostatic | 9dpa | 49.1791359 | 42.25470037 | 45.71691813 | -0.230179197 |
| homeostatic | 9dpa | 413.6077766 | 300.4798559 | 357.0438162 | -0.460103261 |
| homeostatic | 9dpa | 699.867551 | 621.0919807 | 660.4797658 | -0.172435988 |
| homeostatic | 9dpa | 132.7988998 | 29.38612011 | 81.09250994 | -2.172254962 |
| homeostatic | 9dpa | 151.672002 | 32.540812 | 92.106407 | -2.218756853 |
| homeostatic | 9dpa | 308.6332657 | 355.6191047 | 332.1261852 | 0.206721629 |
| homeostatic | 9dpa | 1598.577167 | 1486.742439 | 1542.659803 | -0.103223472 |
| homeostatic | 9dpa | 84.55510133 | 74.16715025 | 79.36112579 | -0.195120553 |
| homeostatic | 9dpa | 132.4249611 | 188.8797064 | 160.6523338 | 0.513564399 |
| homeostatic | 9dpa | 11537.77948 | 14833.84011 | 13185.8098 | 0.362578214 |
| homeostatic | 9dpa | 59.69357103 | 37.27051198 | 48.4820415 | -0.682810153 |
| homeostatic | 9dpa | 12.85340852 | 29.28835073 | 21.07087962 | 1.18704755 |
| homeostatic | 9dpa | 72.94602864 | 60.44071965 | 66.69337415 | -0.274066113 |
| homeostatic | 9dpa | 40.71062559 | 28.73568341 | 34.7231545 | -0.479782424 |
| homeostatic | 9dpa | 210.9624792 | 281.7699512 | 246.3662152 | 0.416460174 |
| homeostatic | 9dpa | 241.0370223 | 198.4679555 | 219.7524889 | -0.281873216 |

| | | | | | |
|---|---|---|---|---|---|
| homeostatic | 9dpa | 749.115378 | 657.8006858 | 703.4580319 | -0.185826345 |
| homeostatic | 9dpa | 87.93136072 | 19.44923868 | 53.6902997 | -2.175466883 |
| homeostatic | 9dpa | 340.9885419 | 292.2341594 | 316.6113506 | -0.22321912 |
| homeostatic | 9dpa | 828.5988576 | 737.8780315 | 783.2384445 | -0.165937695 |
| homeostatic | 9dpa | 1658.713436 | 1825.172021 | 1741.942729 | 0.139036536 |
| homeostatic | 9dpa | 64.6237903 | 25.54872173 | 45.08625601 | -1.341578723 |
| homeostatic | 9dpa | 31.19539874 | 10.48447377 | 20.83993626 | -1.567665614 |
| homeostatic | 9dpa | 14.24762796 | 48.42601466 | 31.33682131 | 1.76463927 |
| homeostatic | 9dpa | 60.12898872 | 48.75242297 | 54.44070584 | -0.29697671 |
| homeostatic | 9dpa | 68.33535574 | 57.5093107 | 62.92233322 | -0.262998226 |
| homeostatic | 9dpa | 27.05903821 | 14.44298447 | 20.75101134 | -0.895417157 |
| homeostatic | 9dpa | 24.99932263 | 11.5574697 | 18.27839616 | -1.095917226 |
| homeostatic | 9dpa | 96.74987943 | 161.5961311 | 129.1730053 | 0.739831638 |
| homeostatic | 9dpa | 68.29976044 | 30.9225546 | 49.61115752 | -1.13746798 |
| homeostatic | 9dpa | 264.1919779 | 231.5711536 | 247.8815658 | -0.193061608 |
| homeostatic | 9dpa | 19.96143855 | 29.06963896 | 24.51553875 | 0.52763379 |
| homeostatic | 9dpa | 128.2167138 | 182.8762616 | 155.5464877 | 0.511653172 |
| homeostatic | 9dpa | 44.91945996 | 33.95066965 | 39.4350648 | -0.392733736 |
| homeostatic | 9dpa | 154.6910084 | 68.21223461 | 111.4516215 | -1.183263301 |
| homeostatic | 9dpa | 51.39988859 | 77.31517524 | 64.35753192 | 0.589870006 |
| homeostatic | 9dpa | 145.6379615 | 166.8467678 | 156.2423646 | 0.186493064 |
| homeostatic | 9dpa | 101.0776654 | 41.03953714 | 71.05860129 | -1.298116453 |
| homeostatic | 9dpa | 100.4205187 | 132.5535826 | 116.4870506 | 0.398890664 |
| homeostatic | 9dpa | 266.3500271 | 217.0872894 | 241.7186582 | -0.298489197 |
| homeostatic | 9dpa | 137.704533 | 162.5112117 | 150.1078723 | 0.243713902 |
| homeostatic | 9dpa | 1876.27792 | 1628.158487 | 1752.218203 | -0.203550105 |
| homeostatic | 9dpa | 22.77891268 | 47.41215803 | 35.09553536 | 1.052296792 |
| homeostatic | 9dpa | 6335.600523 | 7567.105185 | 6951.352854 | 0.25642089 |
| homeostatic | 9dpa | 78.75514406 | 56.87524668 | 67.81519537 | -0.46264878 |
| homeostatic | 9dpa | 52.00012607 | 7.614270513 | 29.80719829 | -2.773621204 |
| homeostatic | 9dpa | 26.38258507 | 82.59200892 | 54.487297 | 1.647026772 |
| homeostatic | 9dpa | 24.39609142 | 46.16681034 | 35.28145088 | 0.915721781 |
| homeostatic | 9dpa | 86.48924617 | 100.4820125 | 93.48562931 | 0.216463503 |
| homeostatic | 9dpa | 48.87509413 | 37.61788168 | 43.24648791 | -0.382778491 |
| homeostatic | 9dpa | 329.0985396 | 400.1557386 | 364.6271391 | 0.283690244 |
| homeostatic | 9dpa | 55.75440836 | 88.99647725 | 72.37544281 | 0.675882326 |
| homeostatic | 9dpa | 604.3877808 | 562.5874219 | 583.4876013 | -0.105937537 |
| homeostatic | 9dpa | 82.5465597 | 124.9018805 | 103.7242201 | 0.598368649 |
| homeostatic | 9dpa | 983.708304 | 887.8219813 | 935.7651427 | -0.147717895 |
| homeostatic | 9dpa | 824.0679601 | 783.5488556 | 803.8084079 | -0.071928488 |
| homeostatic | 9dpa | 597.2120627 | 366.294208 | 481.7531354 | -0.706264946 |
| homeostatic | 9dpa | 202.1471234 | 184.3437058 | 193.2454146 | -0.132588788 |
| homeostatic | 9dpa | 63.46733081 | 51.29931066 | 57.38332074 | -0.316315218 |
| homeostatic | 9dpa | 227.0859201 | 253.7182139 | 240.402067 | 0.159441882 |
| homeostatic | 9dpa | 3286.033988 | 3004.756715 | 3145.395352 | -0.129851079 |

| | | | | | |
|---|---|---|---|---|---|
| homeostatic | 9dpa | 34.84109 | 18.94385324 | 26.89247162 | -0.872379655 |
| homeostatic | 9dpa | 129.1345084 | 108.7737305 | 118.9541194 | -0.24562122 |
| homeostatic | 9dpa | 362.6932917 | 201.4506393 | 282.0719655 | -0.848670884 |
| homeostatic | 9dpa | 43.63472089 | 31.92450425 | 37.77961257 | -0.469953895 |
| homeostatic | 9dpa | 325.2199313 | 350.2962413 | 337.7580863 | 0.103770386 |
| homeostatic | 9dpa | 15.13747991 | 34.38271272 | 24.76009632 | 1.187254637 |
| homeostatic | 9dpa | 41.05831275 | 73.08899291 | 57.07365283 | 0.826723456 |
| homeostatic | 9dpa | 46.77334984 | 30.23475711 | 38.50405347 | -0.633457822 |
| homeostatic | 9dpa | 26.38182215 | 41.16387022 | 33.77284618 | 0.648207644 |
| homeostatic | 9dpa | 40.80167711 | 22.51056804 | 31.65612258 | -0.847608848 |
| homeostatic | 9dpa | 74.66174371 | 65.44397108 | 70.0528574 | -0.200288928 |
| homeostatic | 9dpa | 149.5623329 | 83.05231297 | 116.3073229 | -0.844954084 |
| homeostatic | 9dpa | 48.19473681 | 33.27859938 | 40.7366681 | -0.518770389 |
| homeostatic | 9dpa | 104.2150068 | 64.53288347 | 84.37394514 | -0.690227357 |
| homeostatic | 9dpa | 33.09191788 | 44.74343311 | 38.91767549 | 0.420334128 |
| homeostatic | 9dpa | 95.01455516 | 85.05074898 | 90.03265207 | -0.172467623 |
| homeostatic | 9dpa | 312.1752914 | 249.1846283 | 280.6799598 | -0.32072971 |
| homeostatic | 9dpa | 48.04534496 | 60.31917325 | 54.18225911 | 0.33747101 |
| homeostatic | 9dpa | 34.76657423 | 52.05770122 | 43.41213773 | 0.588120312 |
| homeostatic | 9dpa | 430.4909333 | 345.1956584 | 387.8432958 | -0.317138064 |
| homeostatic | 9dpa | 150.4791864 | 115.0012717 | 132.740229 | -0.390865101 |
| homeostatic | 9dpa | 109.8042564 | 152.4537941 | 131.1290252 | 0.476316617 |
| homeostatic | 9dpa | 24.96094407 | 35.09092401 | 30.02593404 | 0.476507059 |
| homeostatic | 9dpa | 90.0999385 | 67.81159212 | 78.95576531 | -0.411762207 |
| homeostatic | 9dpa | 19.72571623 | 29.78104147 | 24.75337885 | 0.592070557 |
| homeostatic | 9dpa | 110.6650057 | 141.8845299 | 126.2747678 | 0.355069427 |
| homeostatic | 9dpa | 234.2633333 | 210.3037339 | 222.2835336 | -0.160946783 |
| homeostatic | 9dpa | 283.1846707 | 315.397597 | 299.2911339 | 0.154411221 |
| homeostatic | 9dpa | 198.3885868 | 111.3663883 | 154.8774876 | -0.834340033 |
| homeostatic | 9dpa | 39.88277459 | 29.54296647 | 34.71287053 | -0.421053995 |
| homeostatic | 9dpa | 99.22484693 | 60.54044923 | 79.88264808 | -0.712973661 |
| homeostatic | 9dpa | 186.5310961 | 163.2287071 | 174.8799016 | -0.197170227 |
| homeostatic | 9dpa | 53.06083925 | 37.60752631 | 45.33418278 | -0.483531669 |
| homeostatic | 9dpa | 12287.94252 | 11214.04015 | 11750.99134 | -0.13177912 |
| homeostatic | 9dpa | 54.76692884 | 85.77798299 | 70.27245592 | 0.651395545 |
| homeostatic | 9dpa | 37.83158975 | 28.21573066 | 33.0236602 | -0.430948377 |
| homeostatic | 9dpa | 44.27512565 | 59.43545333 | 51.85528949 | 0.420526265 |
| homeostatic | 9dpa | 235.3250719 | 301.6363378 | 268.4807048 | 0.354929744 |
| homeostatic | 9dpa | 340.874803 | 275.9845833 | 308.4296931 | -0.30889854 |
| homeostatic | 9dpa | 22.60890406 | 33.38922293 | 27.99906349 | 0.55928848 |
| homeostatic | 9dpa | 185.6507596 | 297.3463919 | 241.4985758 | 0.680932132 |
| homeostatic | 9dpa | 32.43556834 | 18.23004685 | 25.33280759 | -0.821398252 |
| homeostatic | 9dpa | 71.42891805 | 42.12416916 | 56.77654361 | -0.760207351 |
| homeostatic | 9dpa | 66.44032731 | 213.1121319 | 139.7762296 | 1.681241643 |
| homeostatic | 9dpa | 429.0868929 | 469.5578526 | 449.3223728 | 0.125445681 |

| | | | | | |
|---|---|---|---|---|---|
| homeostatic | 9dpa | 3711.281164 | 4200.555534 | 3955.918349 | 0.179227219 |
| homeostatic | 9dpa | 4836.842058 | 4686.944813 | 4761.893436 | -0.044292261 |
| homeostatic | 9dpa | 966.9419786 | 1164.434618 | 1065.688298 | 0.26853006 |
| homeostatic | 9dpa | 96.09965608 | 21.21246528 | 58.65606068 | -2.178096278 |
| homeostatic | 9dpa | 16.07904251 | 26.82071588 | 21.44987919 | 0.730683829 |
| homeostatic | 9dpa | 7022.844263 | 5692.753999 | 6357.799131 | -0.302839895 |
| homeostatic | 9dpa | 468.8993594 | 354.3199756 | 411.6096675 | -0.404064925 |
| homeostatic | 9dpa | 59.32829447 | 71.73625645 | 65.53227546 | 0.260323422 |
| homeostatic | 9dpa | 77.72186969 | 97.9085601 | 87.81521489 | 0.334256575 |
| homeostatic | 9dpa | 36.88546548 | 227.3096448 | 132.0975551 | 2.623835137 |
| homeostatic | 9dpa | 233.0370895 | 271.6884032 | 252.3627463 | 0.220821608 |
| homeostatic | 9dpa | 10.22093401 | 35.07799773 | 22.64946587 | 1.777955429 |
| homeostatic | 9dpa | 303.0356574 | 283.6520714 | 293.3438644 | -0.098321121 |
| homeostatic | 9dpa | 13.19677368 | 40.57596169 | 26.88636768 | 1.613496225 |
| homeostatic | 9dpa | 34.44998391 | 27.98799701 | 31.21899046 | -0.305919666 |
| homeostatic | 9dpa | 19.54579395 | 64.30095459 | 41.92337427 | 1.714380294 |
| homeostatic | 9dpa | 114.646682 | 93.66904557 | 104.1578638 | -0.300305378 |
| homeostatic | 9dpa | 3230.80015 | 3503.607219 | 3367.203684 | 0.117131103 |
| homeostatic | 9dpa | 286.125112 | 312.3189161 | 299.222014 | 0.122811704 |
| homeostatic | 9dpa | 100.3903489 | 41.60742347 | 70.9988862 | -1.271292243 |
| homeostatic | 9dpa | 318.9969661 | 276.4692747 | 297.7331204 | -0.205054475 |
| homeostatic | 9dpa | 26.71071345 | 6.117395464 | 16.41405446 | -2.119398867 |
| homeostatic | 9dpa | 10654.32705 | 9561.855071 | 10108.09106 | -0.156115718 |
| homeostatic | 9dpa | 105.3808851 | 23.64535291 | 64.51311901 | -2.152613389 |
| homeostatic | 9dpa | 16.07194731 | 47.69501849 | 31.8834829 | 1.565730453 |
| homeostatic | 9dpa | 89.20655639 | 70.25840438 | 79.73248038 | -0.344958744 |
| homeostatic | 9dpa | 7434.564601 | 3642.950339 | 5538.75747 | -1.029186282 |
| homeostatic | 9dpa | 739.2312252 | 665.9000412 | 702.5656332 | -0.152050467 |
| homeostatic | 9dpa | 113.9264513 | 166.8391978 | 140.3828245 | 0.551420147 |
| homeostatic | 9dpa | 11148.43291 | 10008.72523 | 10578.57907 | -0.155393774 |
| homeostatic | 9dpa | 329.074925 | 393.2204882 | 361.1477066 | 0.256353937 |
| homeostatic | 9dpa | 145.2749264 | 168.9024122 | 157.0886693 | 0.211205498 |
| homeostatic | 9dpa | 316.4678972 | 260.5614123 | 288.5146548 | -0.28368038 |
| homeostatic | 9dpa | 156.9635748 | 175.3186035 | 166.1410892 | 0.153453195 |
| homeostatic | 9dpa | 47.5807506 | 29.53648162 | 38.55861611 | -0.677182304 |
| homeostatic | 9dpa | 48905.71983 | 56392.26278 | 52648.9913 | 0.205495673 |
| homeostatic | 9dpa | 2404.148914 | 3119.705677 | 2761.927296 | 0.376065472 |
| homeostatic | 9dpa | 513.8177902 | 473.6459417 | 493.731866 | -0.117365201 |
| homeostatic | 9dpa | 85.07132749 | 67.66181935 | 76.36657342 | -0.327361634 |
| homeostatic | 9dpa | 303.0277908 | 272.6495906 | 287.8386907 | -0.150281211 |
| homeostatic | 9dpa | 39.73953557 | 92.04533817 | 65.89243687 | 1.212185744 |
| homeostatic | 9dpa | 43.71481542 | 96.09104836 | 69.90293189 | 1.136093763 |
| homeostatic | 9dpa | 4076.204377 | 4634.446803 | 4355.32559 | 0.185457663 |
| homeostatic | 9dpa | 31.95116393 | 4.842031154 | 18.39659754 | -2.70755836 |
| homeostatic | 9dpa | 58.55434051 | 49.29926277 | 53.92680164 | -0.250305411 |

| | | | | | |
|---|---|---|---|---|---|
| homeostatic | 9dpa | 468.3948577 | 442.2057869 | 455.3003223 | -0.079432699 |
| homeostatic | 9dpa | 1099.218285 | 788.4528049 | 943.835545 | -0.479387153 |
| homeostatic | 9dpa | 66.2746299 | 10.18496208 | 38.22979599 | -2.695035329 |
| homeostatic | 9dpa | 2058.622264 | 1472.439965 | 1765.531114 | -0.483797665 |
| homeostatic | 9dpa | 16.35156937 | 29.14987062 | 22.75071999 | 0.831366156 |
| homeostatic | 9dpa | 12.22615005 | 54.57807562 | 33.40211283 | 2.155284659 |
| homeostatic | 9dpa | 70.70499951 | 57.70853155 | 64.20676553 | -0.291508857 |
| homeostatic | 9dpa | 33.20196055 | 77.316337 | 55.25914877 | 1.216763365 |
| homeostatic | 9dpa | 101.9609284 | 123.2358609 | 112.5983947 | 0.272383951 |
| homeostatic | 9dpa | 133.4814553 | 154.4726376 | 143.9770465 | 0.205226147 |
| homeostatic | 9dpa | 33.75227911 | 52.42186147 | 43.08707029 | 0.637289156 |
| homeostatic | 9dpa | 265.6470968 | 195.8943648 | 230.7707308 | -0.443130142 |
| homeostatic | 9dpa | 113.470329 | 24.81593773 | 69.14313339 | -2.195470193 |
| homeostatic | 9dpa | 481.4401807 | 536.1647175 | 508.8024491 | 0.157426678 |
| homeostatic | 9dpa | 34.60430686 | 23.53221571 | 29.06826128 | -0.549237696 |
| homeostatic | 9dpa | 48.52148963 | 40.19041824 | 44.35595393 | -0.265108812 |
| homeostatic | 9dpa | 182.0548599 | 148.3279012 | 165.1913805 | -0.296316532 |
| homeostatic | 9dpa | 260.8684422 | 301.7298884 | 281.2991653 | 0.212557787 |
| homeostatic | 9dpa | 203.0676969 | 161.4750675 | 182.2713822 | -0.328632311 |
| homeostatic | 9dpa | 665.8974332 | 565.108489 | 615.5029611 | -0.238055474 |
| homeostatic | 9dpa | 64.89134414 | 14.14860901 | 39.51997658 | -2.199732006 |
| homeostatic | 9dpa | 432.4122291 | 310.719799 | 371.566014 | -0.477643569 |
| homeostatic | 9dpa | 110551.0953 | 116368.6414 | 113459.8683 | 0.074004756 |
| homeostatic | 9dpa | 53.39167141 | 180.2691423 | 116.8304068 | 1.756566914 |
| homeostatic | 9dpa | 2477.774423 | 2283.339855 | 2380.557139 | -0.117550906 |
| homeostatic | 9dpa | 212.3593515 | 124.7047061 | 168.5320288 | -0.771388863 |
| homeostatic | 9dpa | 526.0687608 | 457.5236378 | 491.7961993 | -0.201401637 |
| homeostatic | 9dpa | 88.55745545 | 54.79088444 | 71.67416994 | -0.693293865 |
| homeostatic | 9dpa | 12360.18889 | 13909.77731 | 13134.9831 | 0.170317879 |
| homeostatic | 9dpa | 30.57624684 | 139.3720245 | 84.97413569 | 2.189369597 |
| homeostatic | 9dpa | 158.7975253 | 128.4290475 | 143.6132864 | -0.299602385 |
| homeostatic | 9dpa | 97.98574491 | 75.40165911 | 86.69370201 | -0.373055094 |
| homeostatic | 9dpa | 331.5089958 | 281.9802558 | 306.7446258 | -0.233132373 |
| homeostatic | 9dpa | 34.56086675 | 16.17375764 | 25.36731219 | -1.086289288 |
| homeostatic | 9dpa | 38.75532316 | 50.17112325 | 44.46322321 | 0.36078168 |
| homeostatic | 9dpa | 53.93586305 | 46.14639355 | 50.0411283 | -0.219210483 |
| homeostatic | 9dpa | 405.535543 | 432.3845044 | 418.9600237 | 0.094394899 |
| homeostatic | 9dpa | 65.95860646 | 21.15168311 | 43.55514478 | -1.643097204 |
| homeostatic | 9dpa | 26.28909111 | 33.65095809 | 29.9700246 | 0.372011569 |
| homeostatic | 9dpa | 1060.552661 | 1246.499813 | 1153.526237 | 0.23217535 |
| homeostatic | 9dpa | 136.4636784 | 105.4243133 | 120.9439958 | -0.369691537 |
| homeostatic | 9dpa | 319.4293189 | 279.7458785 | 299.5875987 | -0.186246711 |
| homeostatic | 9dpa | 341.7329543 | 283.8388282 | 312.7858912 | -0.264291546 |
| homeostatic | 9dpa | 517.6448185 | 465.9006109 | 491.7727147 | -0.15334385 |
| homeostatic | 9dpa | 46.78089353 | 83.39567997 | 65.08828675 | 0.836734837 |

| | | | | | |
|---|---|---|---|---|---|
| homeostatic | 9dpa | 516.0992154 | 438.6156955 | 477.3574554 | -0.236052258 |
| homeostatic | 9dpa | 44.94182873 | 59.21572772 | 52.07877823 | 0.40945214 |
| homeostatic | 9dpa | 107.443141 | 32.92866231 | 70.18590167 | -1.70841627 |
| homeostatic | 9dpa | 61.4551408 | 88.45800746 | 74.95657413 | 0.527451122 |
| homeostatic | 9dpa | 665.6958323 | 585.8919767 | 625.7939045 | -0.181078761 |
| homeostatic | 9dpa | 583.5242771 | 480.4610214 | 531.9926493 | -0.281847596 |
| homeostatic | 9dpa | 247.7388801 | 273.6920584 | 260.7154692 | 0.142405059 |
| homeostatic | 9dpa | 142.5871202 | 157.7979084 | 150.1925143 | 0.158172191 |
| homeostatic | 9dpa | 201.0521334 | 330.9726158 | 266.0123746 | 0.719286424 |
| homeostatic | 9dpa | 17.39815086 | 26.861702 | 22.12992643 | 0.630228822 |
| homeostatic | 9dpa | 191.8763463 | 252.9012208 | 222.3887836 | 0.39866861 |
| homeostatic | 9dpa | 154.8174983 | 261.3052154 | 208.0613569 | 0.756161804 |
| homeostatic | 9dpa | 13.58898151 | 31.86880907 | 22.72889529 | 1.229966538 |
| homeostatic | 9dpa | 37.51544439 | 21.2418022 | 29.3786233 | -0.815849629 |
| homeostatic | 9dpa | 35.24869987 | 48.25323225 | 41.75096606 | 0.444627817 |
| homeostatic | 9dpa | 81.71973697 | 55.0217171 | 68.37072704 | -0.568248222 |
| homeostatic | 9dpa | 82.82198175 | 24.7329071 | 53.77744442 | -1.748224446 |
| homeostatic | 9dpa | 54.71420802 | 83.23305107 | 68.97362955 | 0.604515623 |
| homeostatic | 9dpa | 60.2296567 | 69.33004428 | 64.77985049 | 0.191397923 |
| homeostatic | 9dpa | 125.1460234 | 139.4775224 | 132.3117729 | 0.167839683 |
| homeostatic | 9dpa | 75.45963464 | 113.0177783 | 94.23870645 | 0.582114786 |
| homeostatic | 9dpa | 140.276794 | 104.6887664 | 122.4827802 | -0.42712281 |
| homeostatic | 9dpa | 37.1510873 | 27.03803107 | 32.09455919 | -0.456076837 |
| homeostatic | 9dpa | 49.00725165 | 41.47363301 | 45.24044233 | -0.253044991 |
| homeostatic | 9dpa | 27.31098744 | 6.010797295 | 16.66089237 | -2.165561033 |
| homeostatic | 9dpa | 218.9294802 | 173.74214 | 196.3358101 | -0.331311887 |
| homeostatic | 9dpa | 15.96066857 | 70.64014099 | 43.30040478 | 2.144632769 |
| homeostatic | 9dpa | 81.47456827 | 108.426978 | 94.95077312 | 0.41070221 |
| homeostatic | 9dpa | 42.06108559 | 31.81471162 | 36.9378986 | -0.416312584 |
| homeostatic | 9dpa | 122.4407586 | 96.24883509 | 109.3447969 | -0.343256538 |
| homeostatic | 9dpa | 543.378145 | 375.1948403 | 459.2864926 | -0.53375366 |
| homeostatic | 9dpa | 5437.265872 | 6077.303546 | 5757.284709 | 0.160904739 |
| homeostatic | 9dpa | 148.6944611 | 97.09995843 | 122.8972098 | -0.614840843 |
| homeostatic | 9dpa | 52.68083045 | 70.3872933 | 61.53406188 | 0.413081651 |
| homeostatic | 9dpa | 56.33470486 | 82.3936716 | 69.36418823 | 0.546634651 |
| homeostatic | 9dpa | 61.01005325 | 30.31331113 | 45.66168219 | -1.004268555 |
| homeostatic | 9dpa | 96.51140421 | 79.71563568 | 88.11351995 | -0.270168819 |
| homeostatic | 9dpa | 32.44253749 | 5.008997746 | 18.72576762 | -2.681519661 |
| homeostatic | 9dpa | 37.7843128 | 28.51565044 | 33.14998162 | -0.402026618 |
| homeostatic | 9dpa | 1050.333626 | 778.1259704 | 914.2297984 | -0.432595393 |
| homeostatic | 9dpa | 19.44297912 | 1.669665915 | 10.55632252 | -3.517558189 |
| homeostatic | 9dpa | 127.1054718 | 82.73465206 | 104.9200619 | -0.619230944 |
| homeostatic | 9dpa | 440.9724836 | 480.3244207 | 460.6484521 | 0.124212166 |
| homeostatic | 9dpa | 1618.303797 | 2084.085495 | 1851.194646 | 0.364953887 |
| homeostatic | 9dpa | 15.33394389 | 66.74061531 | 41.0372796 | 2.118515859 |

| | | | | | |
|---|---|---|---|---|---|
| homeostatic | 9dpa | 15.33394389 | 66.74061531 | 41.0372796 | 2.118515859 |
| homeostatic | 9dpa | 19.52642944 | 33.27778802 | 26.40210873 | 0.761978397 |
| homeostatic | 9dpa | 70.4220624 | 50.17784758 | 60.29995499 | -0.490211 |
| homeostatic | 9dpa | 47.57616179 | 29.39594501 | 38.4860534 | -0.683427678 |
| homeostatic | 9dpa | 683.9461736 | 601.3620331 | 642.6541033 | -0.186443262 |
| homeostatic | 9dpa | 186.6777571 | 209.9740977 | 198.3259274 | 0.167372566 |
| homeostatic | 9dpa | 32.14387314 | 43.10864685 | 37.62625999 | 0.422989898 |
| homeostatic | 9dpa | 47.63632434 | 39.7882605 | 43.71229242 | -0.257847311 |
| homeostatic | 9dpa | 172.2232691 | 227.4245267 | 199.8238979 | 0.399615359 |
| homeostatic | 9dpa | 346.0441575 | 251.7000103 | 298.8720839 | -0.458860327 |
| homeostatic | 9dpa | 836.4369867 | 1020.084443 | 928.260715 | 0.286664805 |
| homeostatic | 9dpa | 21.08472422 | 31.07026623 | 26.07749522 | 0.543365085 |
| homeostatic | 9dpa | 6.088477721 | 38.96804463 | 22.52826118 | 2.672747217 |
| homeostatic | 9dpa | 192.8161918 | 178.9738178 | 185.8950048 | -0.114650256 |
| homeostatic | 9dpa | 30.033037 | 36.78741501 | 33.410226 | 0.298889215 |
| homeostatic | 9dpa | 10.40915549 | 29.53692649 | 19.97304099 | 1.50700558 |
| homeostatic | 9dpa | 45.71101532 | 33.40404161 | 39.55752846 | -0.458127493 |
| homeostatic | 9dpa | 1693.528767 | 1821.266571 | 1757.397669 | 0.10632944 |
| homeostatic | 9dpa | 34.90193936 | 11.52960125 | 23.2157703 | -1.586081352 |
| homeostatic | 9dpa | 7134.820859 | 6443.876454 | 6789.348657 | -0.14713746 |
| homeostatic | 9dpa | 14.86560524 | 43.08501624 | 28.97531074 | 1.536815194 |
| homeostatic | 9dpa | 5587.744194 | 6454.50759 | 6021.125892 | 0.20799364 |
| homeostatic | 9dpa | 238.318333 | 285.9593082 | 262.1388206 | 0.261231609 |
| homeostatic | 9dpa | 1466.826515 | 1213.946796 | 1340.386656 | -0.272390915 |
| homeostatic | 9dpa | 101.1863009 | 70.90192608 | 86.04411351 | -0.516139965 |
| homeostatic | 9dpa | 55.95871393 | 8.68226276 | 32.32048835 | -2.680302878 |
| homeostatic | 9dpa | 164.6214416 | 210.5720111 | 187.5967263 | 0.350804793 |
| homeostatic | 9dpa | 214.521604 | 235.5023223 | 225.0119631 | 0.130328996 |
| homeostatic | 9dpa | 50.9140843 | 23.17994218 | 37.04701324 | -1.134018883 |
| homeostatic | 9dpa | 120.5731084 | 174.513296 | 147.5432022 | 0.535347128 |
| homeostatic | 9dpa | 26.99079601 | 4.007198197 | 15.4989971 | -2.734753988 |
| homeostatic | 9dpa | 67.32768942 | 52.38343555 | 59.85556248 | -0.355264237 |
| homeostatic | 9dpa | 61.01045118 | 9.449657956 | 35.23005457 | -2.69024657 |
| homeostatic | 9dpa | 193.6860816 | 176.0134927 | 184.8497871 | -0.134040979 |
| homeostatic | 9dpa | 90.82785803 | 61.29322727 | 76.06054265 | -0.566669583 |
| homeostatic | 9dpa | 33.74860359 | 21.06231261 | 27.4054581 | -0.669766559 |
| homeostatic | 9dpa | 51.97953654 | 33.62796787 | 42.8037522 | -0.630393826 |
| homeostatic | 9dpa | 18.97963556 | 35.44153048 | 27.21058302 | 0.899423121 |
| homeostatic | 9dpa | 99.13028715 | 22.11960847 | 60.62494781 | -2.161847041 |
| homeostatic | 9dpa | 964.3670002 | 1133.546203 | 1048.956601 | 0.233883069 |
| homeostatic | 9dpa | 5284.870985 | 5018.460103 | 5151.665544 | -0.07435964 |
| homeostatic | 9dpa | 64.55846011 | 19.92769524 | 42.24307768 | -1.6901666 |
| homeostatic | 9dpa | 66.76790628 | 86.72028928 | 76.74409778 | 0.379991791 |
| homeostatic | 9dpa | 171.2485329 | 108.9710689 | 140.1098009 | -0.654262776 |
| homeostatic | 9dpa | 70.77480654 | 60.49749245 | 65.6361495 | -0.236364741 |

| | | | | | |
|---|---|---|---|---|---|
| homeostatic | 9dpa | 47.28552846 | 104.779549 | 76.03253874 | 1.146430659 |
| homeostatic | 9dpa | 59.28827555 | 69.03256925 | 64.1604224 | 0.211598297 |
| homeostatic | 9dpa | 287.3805308 | 233.9225433 | 260.6515371 | -0.297514946 |
| homeostatic | 9dpa | 349.9750155 | 381.1706728 | 365.5728442 | 0.122430965 |
| homeostatic | 9dpa | 80.13455331 | 102.5057118 | 91.32013258 | 0.359279096 |
| homeostatic | 9dpa | 922.5017678 | 1098.009799 | 1010.255784 | 0.252022729 |
| homeostatic | 9dpa | 86.87772853 | 40.09608989 | 63.48690921 | -1.113159477 |
| homeostatic | 9dpa | 30.11262181 | 22.54010413 | 26.32636297 | -0.431780318 |
| homeostatic | 9dpa | 215.823351 | 188.8362347 | 202.3297929 | -0.196967095 |
| homeostatic | 9dpa | 120.8330474 | 215.9215111 | 168.3772793 | 0.837238672 |
| homeostatic | 9dpa | 55.77070839 | 117.4947835 | 86.63274593 | 1.074041576 |
| homeostatic | 9dpa | 45.3517049 | 36.94073474 | 41.14621982 | -0.314981585 |
| homeostatic | 9dpa | 45.46358686 | 7.028758785 | 26.24617282 | -2.701925654 |
| homeostatic | 9dpa | 172.1706226 | 208.83157 | 190.5010963 | 0.281363729 |
| homeostatic | 9dpa | 638.4384008 | 543.8819528 | 591.1601768 | -0.233788414 |
| homeostatic | 9dpa | 98.47717799 | 149.7056843 | 124.0914312 | 0.601568991 |
| homeostatic | 9dpa | 66.76339488 | 48.79061396 | 57.77700442 | -0.447026283 |
| homeostatic | 9dpa | 102.0332867 | 55.49521819 | 78.76425245 | -0.879070895 |
| homeostatic | 9dpa | 99.55553508 | 112.4512946 | 106.0034148 | 0.190037184 |
| homeostatic | 9dpa | 89.72685364 | 19.48545342 | 54.60615353 | -2.204930318 |
| homeostatic | 9dpa | 258.4184695 | 209.2727579 | 233.8456137 | -0.300750284 |
| homeostatic | 9dpa | 446.8124965 | 500.4594808 | 473.6359886 | 0.164068668 |
| homeostatic | 9dpa | 42.64771982 | 9.441794893 | 26.04475736 | -2.17586603 |
| homeostatic | 9dpa | 34.78248422 | 28.4367674 | 31.60962581 | -0.289811411 |
| homeostatic | 9dpa | 146.5383001 | 127.7048623 | 137.1215812 | -0.206054263 |
| homeostatic | 9dpa | 2728.716804 | 3057.462594 | 2893.089699 | 0.164585645 |
| homeostatic | 9dpa | 823.1687635 | 760.3246319 | 791.7466977 | -0.112710407 |
| homeostatic | 9dpa | 908.4746701 | 802.8188869 | 855.6467785 | -0.177366761 |
| homeostatic | 9dpa | 74.28296229 | 59.25351897 | 66.76824063 | -0.322919758 |
| homeostatic | 9dpa | 508.0054624 | 540.644105 | 524.3247837 | 0.093483456 |
| homeostatic | 9dpa | 217.5465238 | 158.9917389 | 188.2691313 | -0.452099206 |
| homeostatic | 9dpa | 110.4203318 | 81.59831712 | 96.00932445 | -0.433542 |
| homeostatic | 9dpa | 22.90495217 | 3.299517222 | 13.1022347 | -2.798485165 |
| homeostatic | 9dpa | 48.06135008 | 4.34113138 | 26.20124073 | -3.459107994 |
| homeostatic | 9dpa | 17.41363408 | 26.66200273 | 22.03781841 | 0.612469626 |
| homeostatic | 9dpa | 17.06270928 | 28.38196054 | 22.72233491 | 0.743733057 |
| homeostatic | 9dpa | 89.1014337 | 128.8271458 | 108.9642898 | 0.530606039 |
| homeostatic | 9dpa | 21.18981953 | 33.85243784 | 27.52112869 | 0.671132037 |
| homeostatic | 9dpa | 103.7124455 | 114.3855384 | 109.0489919 | 0.145646771 |
| homeostatic | 9dpa | 31.98513229 | 21.71874376 | 26.85193802 | -0.547979695 |
| homeostatic | 9dpa | 5.716287416 | 36.67190828 | 21.19409785 | 2.681629105 |
| homeostatic | 9dpa | 181.9337877 | 112.6161171 | 147.2749524 | -0.69219882 |
| homeostatic | 9dpa | 62080.44807 | 65944.99154 | 64012.7198 | 0.087186575 |
| homeostatic | 9dpa | 186.2514247 | 114.5531502 | 150.4022875 | -0.704766109 |
| homeostatic | 9dpa | 16.04029253 | 25.02420464 | 20.53224858 | 0.650987275 |

| | | | | | |
|---|---|---|---|---|---|
| homeostatic | 9dpa | 49.8301792 | 73.10024879 | 61.46521399 | 0.545153331 |
| homeostatic | 9dpa | 398.8309982 | 430.5708266 | 414.7009124 | 0.113932856 |
| homeostatic | 9dpa | 639.1874094 | 597.0662944 | 618.1268519 | -0.096922714 |
| homeostatic | 9dpa | 175.3485572 | 79.50430164 | 127.4264294 | -1.142892103 |
| homeostatic | 9dpa | 72.86382154 | 111.0118155 | 91.9378185 | 0.605082764 |
| homeostatic | 9dpa | 61.20948075 | 35.00044012 | 48.10496044 | -0.80697674 |
| homeostatic | 9dpa | 81.4721037 | 127.9374054 | 104.7047546 | 0.651953732 |
| homeostatic | 9dpa | 199.2565104 | 155.2552944 | 177.2559024 | -0.360485998 |
| homeostatic | 9dpa | 34.03419701 | 41.72560453 | 37.87990077 | 0.293349654 |
| homeostatic | 9dpa | 167.5413123 | 146.010106 | 156.7757091 | -0.20575827 |
| homeostatic | 9dpa | 94.8095266 | 113.545592 | 104.1775593 | 0.264462286 |
| homeostatic | 9dpa | 43.67969658 | 29.85104297 | 36.76536978 | -0.547360111 |
| homeostatic | 9dpa | 83.0073801 | 98.59990769 | 90.8036439 | 0.250560579 |
| homeostatic | 9dpa | 141.3958841 | 156.4771719 | 148.936528 | 0.148829602 |
| homeostatic | 9dpa | 56.28347568 | 95.07832242 | 75.68089905 | 0.75544872 |
| homeostatic | 9dpa | 4234.282413 | 3811.026686 | 4022.65455 | -0.151249301 |
| homeostatic | 9dpa | 27.69997388 | 35.68070146 | 31.69033767 | 0.357863367 |
| homeostatic | 9dpa | 56.978398 | 35.03931815 | 46.00885808 | -0.699862123 |
| homeostatic | 9dpa | 84.60182153 | 98.74256838 | 91.67219495 | 0.234058582 |
| homeostatic | 9dpa | 30.20288037 | 10.13350009 | 20.16819023 | -1.569827619 |
| homeostatic | 9dpa | 135.4184689 | 121.6611692 | 128.5398191 | -0.158329533 |
| homeostatic | 9dpa | 35.55177536 | 60.3246478 | 47.93821158 | 0.767143081 |
| homeostatic | 9dpa | 38.69966736 | 55.90602506 | 47.30284621 | 0.535012642 |
| homeostatic | 9dpa | 44.29220431 | 19.63053695 | 31.96137063 | -1.16897858 |
| homeostatic | 9dpa | 63.24017073 | 84.76673394 | 74.00345234 | 0.421010481 |
| homeostatic | 9dpa | 79.44551424 | 47.38179599 | 63.41365512 | -0.744880305 |
| homeostatic | 9dpa | 251.8480425 | 314.5309341 | 283.1894883 | 0.319683791 |
| homeostatic | 9dpa | 112.5914664 | 128.5025735 | 120.54702 | 0.183185125 |
| homeostatic | 9dpa | 28.80704642 | 36.87450314 | 32.84077478 | 0.343762031 |
| homeostatic | 9dpa | 150.6083418 | 15.52789301 | 83.0681174 | -3.274881559 |
| homeostatic | 9dpa | 36.27066642 | 60.344821 | 48.30774371 | 0.734514339 |
| homeostatic | 9dpa | 155.2893844 | 114.1483636 | 134.718874 | -0.437715342 |
| homeostatic | 9dpa | 91.13754895 | 70.1730672 | 80.65530808 | -0.386006038 |
| homeostatic | 9dpa | 56.15083589 | 19.58933224 | 37.87008406 | -1.515273145 |
| homeostatic | 9dpa | 72.41958086 | 56.35754999 | 64.38856543 | -0.360500682 |
| homeostatic | 9dpa | 15.47912353 | 32.32121879 | 23.90017116 | 1.057778726 |
| homeostatic | 9dpa | 54.56581217 | 12.52952653 | 33.54766935 | -2.130216579 |
| homeostatic | 9dpa | 6.666576385 | 28.35323882 | 17.5099076 | 2.092361958 |
| homeostatic | 9dpa | 36.71069972 | 30.45539481 | 33.58304726 | -0.278167179 |
| homeostatic | 9dpa | 69.76296665 | 28.92003424 | 49.34150044 | -1.2695665 |
| homeostatic | 9dpa | 1422.046662 | 1559.257218 | 1490.65194 | 0.13380484 |
| homeostatic | 9dpa | 108.9534908 | 88.37746543 | 98.66547814 | -0.30031503 |
| homeostatic | 9dpa | 47.08405373 | 31.37862662 | 39.23134018 | -0.584160764 |
| homeostatic | 9dpa | 26.74409438 | 38.93356643 | 32.83883041 | 0.541865122 |
| homeostatic | 9dpa | 62.01131853 | 72.58258164 | 67.29695009 | 0.218970188 |

| | | | | | |
|---|---|---|---|---|---|
| homeostatic | 9dpa | 94.43665372 | 157.6273283 | 126.031991 | 0.738280245 |
| homeostatic | 9dpa | 137.9727768 | 35.92469124 | 86.94873404 | -1.943488185 |
| homeostatic | 9dpa | 1486.57209 | 1354.959294 | 1420.765692 | -0.134511208 |
| homeostatic | 9dpa | 265.373997 | 222.4309147 | 243.9024558 | -0.25946007 |
| homeostatic | 9dpa | 64.84358544 | 10.15236068 | 37.49797306 | -2.676467987 |
| homeostatic | 9dpa | 32.88804751 | 18.92991272 | 25.90898012 | -0.786197217 |
| homeostatic | 9dpa | 92.79037587 | 51.46341828 | 72.12689707 | -0.851731065 |
| homeostatic | 9dpa | 558.7320546 | 609.8562165 | 584.2941356 | 0.123792457 |
| homeostatic | 9dpa | 29.22413841 | 89.50466814 | 59.36440327 | 1.614432741 |
| homeostatic | 9dpa | 44.21005867 | 66.34050484 | 55.27528176 | 0.590837136 |
| homeostatic | 9dpa | 116.5027029 | 158.8506178 | 137.6766603 | 0.448487109 |
| homeostatic | 9dpa | 62.42844666 | 18.66248826 | 40.54546746 | -1.745853895 |
| homeostatic | 9dpa | 86.83510764 | 65.03994261 | 75.93752512 | -0.412284179 |
| homeostatic | 9dpa | 99.46014295 | 79.23473695 | 89.34743995 | -0.332596551 |
| homeostatic | 9dpa | 101.6890753 | 76.03513099 | 88.86210313 | -0.421536401 |
| homeostatic | 9dpa | 723.5236292 | 831.9075905 | 777.7156098 | 0.203796763 |
| homeostatic | 9dpa | 901.4197787 | 1039.496046 | 970.4579125 | 0.205513276 |
| homeostatic | 9dpa | 71.15321749 | 92.30263494 | 81.72792621 | 0.373058106 |
| homeostatic | 9dpa | 16.34850923 | 53.00712062 | 34.67781493 | 1.696930725 |
| homeostatic | 9dpa | 255.4070154 | 285.927339 | 270.6671772 | 0.163932967 |
| homeostatic | 9dpa | 84.95636169 | 48.59861946 | 66.77749058 | -0.798249565 |
| homeostatic | 9dpa | 49.62475295 | 35.41792717 | 42.52134006 | -0.486188931 |
| homeostatic | 9dpa | 41.64636758 | 71.38541162 | 56.5158896 | 0.780401665 |
| homeostatic | 9dpa | 386.1700166 | 224.0310576 | 305.1005371 | -0.784448125 |
| homeostatic | 9dpa | 40.65700124 | 26.17242926 | 33.41471525 | -0.632705531 |
| homeostatic | 9dpa | 135.8646201 | 157.4659252 | 146.6652727 | 0.214263307 |
| homeostatic | 9dpa | 1007.720487 | 1877.325466 | 1442.522977 | 0.897582326 |
| homeostatic | 9dpa | 95.77521023 | 30.01420996 | 62.89471009 | -1.674093648 |
| homeostatic | 9dpa | 140.5955473 | 62.74185442 | 101.6687009 | -1.160758242 |
| homeostatic | 9dpa | 30.43408023 | 47.94761127 | 39.19084575 | 0.650389736 |
| homeostatic | 9dpa | 6.794625895 | 29.1388694 | 17.96674765 | 2.095625169 |
| homeostatic | 9dpa | 105.2864507 | 135.7734503 | 120.5299505 | 0.365030426 |
| homeostatic | 9dpa | 207.7023434 | 272.1456631 | 239.9240032 | 0.386532355 |
| homeostatic | 9dpa | 1106.632589 | 901.9350117 | 1004.2838 | -0.295032687 |
| homeostatic | 9dpa | 72.94016235 | 56.92100566 | 64.93058401 | -0.371398315 |
| homeostatic | 9dpa | 46.89445388 | 37.62925989 | 42.26185688 | -0.332157811 |
| homeostatic | 9dpa | 65.65674869 | 80.82039588 | 73.23857229 | 0.302567388 |
| homeostatic | 9dpa | 604.0829528 | 459.9265796 | 532.0047662 | -0.393950641 |
| homeostatic | 9dpa | 15.64085905 | 35.24950471 | 25.44518188 | 1.176395191 |
| homeostatic | 9dpa | 102.6169615 | 48.55432896 | 75.58564522 | -1.078849688 |
| homeostatic | 9dpa | 301.8827327 | 138.9494517 | 220.4160922 | -1.118890715 |
| homeostatic | 9dpa | 32.56786333 | 18.43318147 | 25.5005224 | -0.819094015 |
| homeostatic | 9dpa | 16.36936851 | 106.0554952 | 61.21243185 | 2.695574853 |
| homeostatic | 9dpa | 137.6825906 | 97.59451874 | 117.6385547 | -0.491429649 |
| homeostatic | 9dpa | 67.17661612 | 58.1001427 | 62.63837941 | -0.197349444 |

| | | | | | |
|---|---|---|---|---|---|
| homeostatic | 9dpa | 6.120701513 | 37.65874431 | 21.88972291 | 2.624633649 |
| homeostatic | 9dpa | 86.65322273 | 8.348329577 | 47.50077615 | -3.370618169 |
| homeostatic | 9dpa | 19235.70659 | 17246.5515 | 18241.12904 | -0.157400045 |
| homeostatic | 9dpa | 110.9738885 | 35.89964876 | 73.43676863 | -1.62666655 |
| homeostatic | 9dpa | 57.07677537 | 74.4610347 | 65.76890504 | 0.392692972 |
| homeostatic | 9dpa | 93.07884673 | 39.48516801 | 66.28200737 | -1.235231255 |
| homeostatic | 9dpa | 49.95773165 | 58.67565555 | 54.3166936 | 0.226779292 |
| homeostatic | 9dpa | 76.9227049 | 53.81774565 | 65.37022527 | -0.51401389 |
| homeostatic | 9dpa | 45.06040119 | 30.60811674 | 37.83425897 | -0.544963747 |
| homeostatic | 9dpa | 42.30999351 | 13.81665436 | 28.06332394 | -1.613886172 |
| homeostatic | 9dpa | 172.560899 | 125.0383499 | 148.7996244 | -0.466998641 |
| homeostatic | 9dpa | 8.34346947 | 51.5975188 | 29.97049413 | 2.624795877 |
| homeostatic | 9dpa | 56.89299088 | 85.07772298 | 70.98535693 | 0.57927021 |
| homeostatic | 9dpa | 101.152617 | 88.01726748 | 94.58494226 | -0.213522613 |
| homeostatic | 9dpa | 447.2245486 | 412.6198378 | 429.9221932 | -0.111699259 |
| homeostatic | 9dpa | 37.36570785 | 29.67965521 | 33.52268153 | -0.345740148 |
| homeostatic | 9dpa | 67.34255484 | 56.1405747 | 61.74156477 | -0.270467757 |
| homeostatic | 9dpa | 258.0464357 | 330.377308 | 294.2118719 | 0.357428058 |
| homeostatic | 9dpa | 38.7961766 | 23.62771533 | 31.21194596 | -0.709053163 |
| homeostatic | 9dpa | 63.95394465 | 10.18496208 | 37.06945337 | -2.643981452 |
| homeostatic | 9dpa | 167.302263 | 148.6083567 | 157.9553099 | -0.179724307 |
| homeostatic | 9dpa | 236.0950307 | 172.5757969 | 204.3354138 | -0.453459577 |
| homeostatic | 9dpa | 162.1246325 | 145.5275007 | 153.8260666 | -0.162500605 |
| homeostatic | 9dpa | 3017.583904 | 2311.931847 | 2664.757875 | -0.384523097 |
| homeostatic | 9dpa | 44.75740736 | 32.58718785 | 38.6722976 | -0.458052901 |
| homeostatic | 9dpa | 190.7904152 | 135.5227051 | 163.1565601 | -0.493721431 |
| homeostatic | 9dpa | 40.82891529 | 107.4691453 | 74.1490303 | 1.39661868 |
| homeostatic | 9dpa | 9.721574042 | 40.18613456 | 24.9538543 | 2.049965337 |
| homeostatic | 9dpa | 16.0731718 | 36.56785903 | 26.32051542 | 1.187857061 |
| homeostatic | 9dpa | 154.1094971 | 92.73687802 | 123.4231876 | -0.732783914 |
| homeostatic | 9dpa | 28.49959023 | 38.14824423 | 33.32391723 | 0.425769264 |
| homeostatic | 9dpa | 664.1115715 | 779.6631488 | 721.8873602 | 0.230626367 |
| homeostatic | 9dpa | 8925.915438 | 9365.816488 | 9145.865963 | 0.069305873 |
| homeostatic | 9dpa | 368.8908445 | 424.5878199 | 396.7393322 | 0.203523716 |
| homeostatic | 9dpa | 288.8633659 | 267.4390706 | 278.1512183 | -0.114782554 |
| homeostatic | 9dpa | 1655.715685 | 1975.121881 | 1815.418783 | 0.254555966 |
| homeostatic | 9dpa | 68.6839068 | 112.1832068 | 90.43355679 | 0.704502587 |
| homeostatic | 9dpa | 207.5500649 | 138.7813046 | 173.1656847 | -0.584039313 |
| homeostatic | 9dpa | 33.2798334 | 25.30921691 | 29.29452516 | -0.406546782 |
| homeostatic | 9dpa | 44.70850646 | 9.687740848 | 27.19812366 | -2.208209557 |
| homeostatic | 9dpa | 29.42557175 | 18.92405961 | 24.17481568 | -0.63158814 |
| homeostatic | 9dpa | 403.0683579 | 360.9498649 | 382.0091114 | -0.160988965 |
| homeostatic | 9dpa | 71.57321895 | 60.80709397 | 66.19015646 | -0.232285567 |
| homeostatic | 9dpa | 66.54594234 | 49.06177413 | 57.80385824 | -0.445873818 |
| homeostatic | 9dpa | 46.25347529 | 36.52611707 | 41.38979618 | -0.324909501 |

| | | | | | |
|---|---|---|---|---|---|
| homeostatic | 9dpa | 89.42589986 | 40.1826043 | 64.80425208 | -1.152877051 |
| homeostatic | 9dpa | 29.42997565 | 134.2409502 | 81.83546294 | 2.189923085 |
| homeostatic | 9dpa | 28.93065265 | 22.30222647 | 25.61643956 | -0.396195594 |
| homeostatic | 9dpa | 90.14460382 | 70.11404456 | 80.12932419 | -0.351526902 |
| homeostatic | 9dpa | 129.5108687 | 289.0395471 | 209.2752079 | 1.15798967 |
| homeostatic | 9dpa | 164.3171991 | 239.5855986 | 201.9513988 | 0.545134366 |
| homeostatic | 9dpa | 31.02520825 | 38.12406125 | 34.57463475 | 0.298718104 |
| homeostatic | 9dpa | 28.03049677 | 17.88876508 | 22.95963093 | -0.636410692 |
| homeostatic | 9dpa | 79.46921299 | 12.75703824 | 46.11312561 | -2.638853076 |
| homeostatic | 9dpa | 96.84736364 | 44.95899953 | 70.90318159 | -1.107662634 |
| homeostatic | 9dpa | 69.68785661 | 85.30647528 | 77.49716594 | 0.286521739 |
| homeostatic | 9dpa | 73.10976354 | 11.61273191 | 42.36124772 | -2.65971393 |
| homeostatic | 9dpa | 558.753184 | 479.2528251 | 519.0030046 | -0.222815188 |
| homeostatic | 9dpa | 46.01636517 | 61.76747523 | 53.8919202 | 0.435006186 |
| homeostatic | 9dpa | 184.8057309 | 217.6181632 | 201.211947 | 0.231214724 |
| homeostatic | 9dpa | 546.2902098 | 592.1555517 | 569.2228807 | 0.11663608 |
| homeostatic | 9dpa | 155.1701001 | 123.439584 | 139.304842 | -0.332095727 |
| homeostatic | 9dpa | 35.12090009 | 8.375697564 | 21.74829883 | -2.070767418 |
| homeostatic | 9dpa | 102.7049175 | 92.49735808 | 97.60113779 | -0.162767509 |
| homeostatic | 9dpa | 151.963048 | 119.0795077 | 135.5212778 | -0.354612159 |
| homeostatic | 9dpa | 8.068197449 | 49.61972377 | 28.84396061 | 2.622707451 |
| homeostatic | 9dpa | 439.2265845 | 406.9127683 | 423.0696764 | -0.110410453 |
| homeostatic | 9dpa | 123.5362456 | 39.55386308 | 81.54505433 | -1.643509934 |
| homeostatic | 9dpa | 215.2615681 | 244.7862513 | 230.0239097 | 0.186257817 |
| homeostatic | 9dpa | 325.3176158 | 287.5773442 | 306.44748 | -0.177539411 |
| homeostatic | 9dpa | 66.2022535 | 53.88736511 | 60.04480931 | -0.29935628 |
| homeostatic | 9dpa | 1269.769051 | 1196.171431 | 1232.970241 | -0.086022134 |
| homeostatic | 9dpa | 67.71133024 | 77.0479946 | 72.37966242 | 0.190094101 |
| homeostatic | 9dpa | 220.2153221 | 239.4526722 | 229.8339972 | 0.122714325 |
| homeostatic | 9dpa | 5571.138598 | 6065.613133 | 5818.375866 | 0.122441008 |
| homeostatic | 9dpa | 578.4273851 | 612.4890632 | 595.4582241 | 0.081787281 |
| homeostatic | 9dpa | 46.35901226 | 29.31403824 | 37.83652525 | -0.649519084 |
| homeostatic | 9dpa | 26.36378921 | 34.90345409 | 30.63362165 | 0.407402249 |
| homeostatic | 9dpa | 17576.80756 | 19744.02793 | 18660.41775 | 0.167772047 |
| homeostatic | 9dpa | 6892.283741 | 6215.903201 | 6554.093471 | -0.148741535 |
| homeostatic | 9dpa | 62.86160089 | 29.26350899 | 46.06255494 | -1.101988964 |
| homeostatic | 9dpa | 133.0966022 | 161.8896742 | 147.4931382 | 0.288464782 |
| homeostatic | 9dpa | 423.843882 | 400.0612059 | 411.952544 | -0.083816614 |
| homeostatic | 9dpa | 76.0818475 | 92.16206833 | 84.12195792 | 0.271375854 |
| homeostatic | 9dpa | 21.06619229 | 32.95481305 | 27.01050267 | 0.639943597 |
| homeostatic | 9dpa | 177.0493347 | 147.1487425 | 162.0990386 | -0.263633534 |
| homeostatic | 9dpa | 83.47964154 | 66.97715749 | 75.22839952 | -0.329974407 |
| homeostatic | 9dpa | 491.6486898 | 405.1512078 | 448.3999488 | -0.278675754 |
| homeostatic | 9dpa | 34.00714535 | 5.197311876 | 19.60222861 | -2.709635077 |
| homeostatic | 9dpa | 13.5112248 | 82.97360818 | 48.24241649 | 2.618576059 |

| | | | | | |
|---|---|---|---|---|---|
| homeostatic | 9dpa | 41.28805499 | 33.96291088 | 37.62548294 | -0.302176459 |
| homeostatic | 9dpa | 4783.645472 | 4208.000112 | 4495.822792 | -0.185080162 |
| homeostatic | 9dpa | 207.5157516 | 235.100789 | 221.3082703 | 0.180506765 |
| homeostatic | 9dpa | 229.8550981 | 212.3450539 | 221.100076 | -0.106528979 |
| homeostatic | 9dpa | 105.1806794 | 10.15236068 | 57.66652006 | -3.373831105 |
| homeostatic | 9dpa | 230.281732 | 162.8190074 | 196.5503697 | -0.497545842 |
| homeostatic | 9dpa | 116.7429039 | 193.5332862 | 155.138095 | 0.727548741 |
| homeostatic | 9dpa | 29.97554697 | 2.791899188 | 16.38372308 | -3.427086753 |
| homeostatic | 9dpa | 58.42599181 | 72.59063339 | 65.5083126 | 0.301919885 |
| homeostatic | 9dpa | 122.1197646 | 106.7100739 | 114.4149193 | -0.192321461 |
| homeostatic | 9dpa | 51.07890815 | 69.86005151 | 60.46947983 | 0.447704143 |
| homeostatic | 9dpa | 629.4003705 | 518.8097944 | 574.1050824 | -0.280659164 |
| homeostatic | 9dpa | 75.32002886 | 48.6195149 | 61.96977188 | -0.626626415 |
| homeostatic | 9dpa | 62.55341326 | 52.79793989 | 57.67567658 | -0.236750451 |
| homeostatic | 9dpa | 743.3583244 | 807.5749295 | 775.466627 | 0.121650104 |
| homeostatic | 9dpa | 14.20644802 | 87.09796494 | 50.65220648 | 2.614022294 |
| homeostatic | 9dpa | 100.095377 | 40.53098424 | 70.31318061 | -1.302581323 |
| homeostatic | 9dpa | 80.49971053 | 93.33829015 | 86.91900034 | 0.220721779 |
| homeostatic | 9dpa | 106.5691523 | 168.120308 | 137.3447301 | 0.658032877 |
| homeostatic | 9dpa | 96.28246578 | 55.81237201 | 76.04741889 | -0.7934633 |
| homeostatic | 9dpa | 113.6372401 | 76.02642449 | 94.83183229 | -0.580622207 |
| homeostatic | 9dpa | 347.4191378 | 316.3281664 | 331.8736521 | -0.13298419 |
| homeostatic | 9dpa | 36.37811387 | 19.18601276 | 27.78206332 | -0.92856839 |
| homeostatic | 9dpa | 10.74490544 | 34.45144098 | 22.59817321 | 1.684129252 |
| homeostatic | 9dpa | 684.5028907 | 601.7406011 | 643.1217459 | -0.186216644 |
| homeostatic | 9dpa | 79.04938992 | 68.36058089 | 73.70498541 | -0.203957328 |
| homeostatic | 9dpa | 3572.724462 | 3893.787728 | 3733.256095 | 0.124186844 |
| homeostatic | 9dpa | 51.32308438 | 92.51765413 | 71.92036926 | 0.850506485 |
| homeostatic | 9dpa | 140.009035 | 126.7872028 | 133.3981189 | -0.150763487 |
| homeostatic | 9dpa | 375.1250681 | 261.2104638 | 318.1677659 | -0.524475742 |
| homeostatic | 9dpa | 11.27495874 | 116.8098542 | 64.04240647 | 3.370899787 |
| homeostatic | 9dpa | 139.5612256 | 103.0875485 | 121.324387 | -0.433502643 |
| homeostatic | 9dpa | 21.94286516 | 93.48851627 | 57.71569071 | 2.090095687 |
| homeostatic | 9dpa | 15.8282055 | 32.55235684 | 24.19028117 | 1.043335189 |
| homeostatic | 9dpa | 316.9674242 | 144.9767764 | 230.9721003 | -1.127944556 |
| homeostatic | 9dpa | 52.83179855 | 16.78021221 | 34.80600538 | -1.650615378 |
| homeostatic | 9dpa | 26.42097746 | 46.06954253 | 36.24526 | 0.794491252 |
| homeostatic | 9dpa | 2393.349604 | 2178.844002 | 2286.096803 | -0.13558855 |
| homeostatic | 9dpa | 34.56723404 | 8.268450711 | 21.41784237 | -2.063464559 |
| homeostatic | 9dpa | 68.63839313 | 47.33793917 | 57.98816615 | -0.538049992 |
| homeostatic | 9dpa | 164.3008329 | 72.39597914 | 118.348406 | -1.180522297 |
| homeostatic | 9dpa | 141.9065929 | 274.757752 | 208.3321724 | 0.953582546 |
| homeostatic | 9dpa | 43.98976288 | 7.087243467 | 25.53850317 | -2.633581643 |
| homeostatic | 9dpa | 44.50090935 | 26.79801137 | 35.64946036 | -0.73237386 |
| homeostatic | 9dpa | 589.8698312 | 540.6204206 | 565.2451259 | -0.124883206 |

| | | | | | |
|---|---|---|---|---|---|
| homeostatic | 9dpa | 12.13326053 | 51.57952848 | 31.8563945 | 2.084988688 |
| homeostatic | 9dpa | 46.38703921 | 36.74554066 | 41.56628994 | -0.322170507 |
| homeostatic | 9dpa | 67.81756604 | 94.8160575 | 81.31681177 | 0.479742026 |
| homeostatic | 9dpa | 261.9100284 | 235.6048895 | 248.7574589 | -0.152111585 |
| homeostatic | 9dpa | 2929.760866 | 2639.793209 | 2784.777037 | -0.15042968 |
| homeostatic | 9dpa | 580.9174727 | 704.7616936 | 642.8395831 | 0.279713602 |
| homeostatic | 9dpa | 83.18676818 | 70.1095033 | 76.64813574 | -0.251488493 |
| homeostatic | 9dpa | 25.89945837 | 34.57624964 | 30.237854 | 0.419394604 |
| homeostatic | 9dpa | 142.7110525 | 123.8784276 | 133.2947401 | -0.201039545 |
| homeostatic | 9dpa | 648.632606 | 719.1785266 | 683.9055663 | 0.148441512 |
| homeostatic | 9dpa | 343.1718484 | 276.8871874 | 310.0295179 | -0.313076707 |
| homeostatic | 9dpa | 139.9166911 | 104.8859272 | 122.4013091 | -0.419420157 |
| homeostatic | 9dpa | 21.04840467 | 49.43341043 | 35.24090755 | 1.233115357 |
| homeostatic | 9dpa | 59.24281994 | 67.27054841 | 63.25668418 | 0.190830138 |
| homeostatic | 9dpa | 86.66336491 | 35.3211276 | 60.99224625 | -1.295407131 |
| homeostatic | 9dpa | 17.16026597 | 34.48719344 | 25.82372971 | 1.000315469 |
| homeostatic | 9dpa | 1315.729262 | 1060.211173 | 1187.970217 | -0.311604593 |
| homeostatic | 9dpa | 308.643583 | 335.7148718 | 322.1792274 | 0.123397571 |
| homeostatic | 9dpa | 2410.981452 | 2833.807864 | 2622.394658 | 0.233018615 |
| homeostatic | 9dpa | 20.55157976 | 36.78533038 | 28.66845507 | 0.85107687 |
| homeostatic | 9dpa | 41.20366513 | 33.63052154 | 37.41709333 | -0.298711146 |
| homeostatic | 9dpa | 67.728091 | 37.38647051 | 52.55728076 | -0.861584607 |
| homeostatic | 9dpa | 549.1661789 | 691.0712969 | 620.1187379 | 0.331991863 |
| homeostatic | 9dpa | 81.22098786 | 152.2583295 | 116.7396587 | 0.905259299 |
| homeostatic | 9dpa | 992.9617592 | 1143.558931 | 1068.260345 | 0.203268269 |
| homeostatic | 9dpa | 23.58670213 | 31.93527166 | 27.76098689 | 0.419310468 |
| homeostatic | 9dpa | 23.74697349 | 14.09919739 | 18.92308544 | -0.739411346 |
| homeostatic | 9dpa | 280.3343442 | 238.0450291 | 259.1896866 | -0.234534542 |
| homeostatic | 9dpa | 55.3973755 | 46.99145597 | 51.19441573 | -0.249296717 |
| homeostatic | 9dpa | 61.9187899 | 95.88582668 | 78.90230829 | 0.635832215 |
| homeostatic | 9dpa | 41.51725836 | 34.49552697 | 38.00639267 | -0.281981977 |
| homeostatic | 9dpa | 40.61920095 | 231.4954526 | 136.0573268 | 2.511177461 |
| homeostatic | 9dpa | 557.5751474 | 487.0161986 | 522.295673 | -0.196820815 |
| homeostatic | 9dpa | 590.9259514 | 342.437169 | 466.6815602 | -0.787780011 |
| homeostatic | 9dpa | 93.73191955 | 81.79911466 | 87.7655171 | -0.200769573 |
| homeostatic | 9dpa | 111.2168306 | 75.16417331 | 93.19050195 | -0.571196305 |
| homeostatic | 9dpa | 313.6674773 | 340.7960987 | 327.231788 | 0.120923535 |
| homeostatic | 9dpa | 1373.283299 | 1436.30933 | 1404.796315 | 0.06631428 |
| homeostatic | 9dpa | 521.6376061 | 446.4452112 | 484.0414087 | -0.22408921 |
| homeostatic | 9dpa | 14.9474557 | 28.34765661 | 21.64755616 | 0.926839043 |
| homeostatic | 9dpa | 179.9189924 | 153.6620014 | 166.7904969 | -0.226999324 |
| homeostatic | 9dpa | 20.41793512 | 6.737137167 | 13.57753614 | -1.594165209 |
| homeostatic | 9dpa | 37.07243109 | 8.207288565 | 22.63985983 | -2.172970663 |
| homeostatic | 9dpa | 913.0463918 | 837.2205619 | 875.1334768 | -0.12391299 |
| homeostatic | 9dpa | 40.95264627 | 54.68826146 | 47.82045386 | 0.415541534 |

| | | | | | |
|---|---|---|---|---|---|
| homeostatic | 9dpa | 1564.123896 | 1733.576047 | 1648.849971 | 0.147398334 |
| homeostatic | 9dpa | 21.23265892 | 9.278455346 | 15.25555713 | -1.194693104 |
| homeostatic | 9dpa | 36.70769063 | 29.82738054 | 33.26753558 | -0.305544109 |
| homeostatic | 9dpa | 1260.583849 | 1355.328616 | 1307.956232 | 0.106274766 |
| homeostatic | 9dpa | 159.003698 | 121.2536505 | 140.1286743 | -0.389891418 |
| homeostatic | 9dpa | 8.874698462 | 92.45309846 | 50.66389846 | 3.381692764 |
| homeostatic | 9dpa | 111.6309807 | 241.5795539 | 176.6052673 | 1.112472839 |
| homeostatic | 9dpa | 1.818818723 | 19.60620316 | 10.71251094 | 3.431219512 |
| homeostatic | 9dpa | 69.50767275 | 60.72195013 | 65.11481144 | -0.202452569 |
| homeostatic | 9dpa | 19.14516129 | 35.17057724 | 27.15786927 | 0.875716878 |
| homeostatic | 9dpa | 68681.65546 | 77800.20247 | 73240.92896 | 0.179855533 |
| homeostatic | 9dpa | 344.3504586 | 285.6222117 | 314.9863352 | -0.270182859 |
| homeostatic | 9dpa | 586.3336126 | 630.8277556 | 608.5806841 | 0.104085968 |
| homeostatic | 9dpa | 97.79796703 | 62.70201383 | 80.24999043 | -0.648394933 |
| homeostatic | 9dpa | 143.4243531 | 124.016548 | 133.7204505 | -0.213734007 |
| homeostatic | 9dpa | 69.48097008 | 93.79033902 | 81.63565455 | 0.438235881 |
| homeostatic | 9dpa | 3137.758768 | 2777.603549 | 2957.681158 | -0.176092158 |
| homeostatic | 9dpa | 31.70833458 | 21.48829658 | 26.59831558 | -0.543483727 |
| homeostatic | 9dpa | 99.53076165 | 65.71603217 | 82.62339691 | -0.590820315 |
| homeostatic | 9dpa | 215.6046121 | 162.3763196 | 188.9904658 | -0.406801691 |
| homeostatic | 9dpa | 37.72402202 | 8.385971439 | 23.05499673 | -2.175584094 |
| homeostatic | 9dpa | 20.00879804 | 40.63004655 | 30.31942229 | 1.017286093 |
| homeostatic | 9dpa | 56.11047421 | 66.20539814 | 61.15793617 | 0.229008238 |
| homeostatic | 9dpa | 49.73430349 | 160.0842449 | 104.9092742 | 1.687254436 |
| homeostatic | 9dpa | 15.10366062 | 27.45507609 | 21.27936835 | 0.85457605 |
| homeostatic | 9dpa | 263.5980899 | 221.9077062 | 242.7528981 | -0.253319385 |
| homeostatic | 9dpa | 1104.117206 | 1404.80931 | 1254.463258 | 0.347882228 |
| homeostatic | 9dpa | 30.2153893 | 22.36186825 | 26.28862878 | -0.424296708 |
| homeostatic | 9dpa | 19.23913306 | 35.59156124 | 27.41534715 | 0.883957849 |
| homeostatic | 9dpa | 17.24924972 | 106.6621706 | 61.95571014 | 2.629477955 |
| homeostatic | 9dpa | 93.64839287 | 73.93937037 | 83.79388162 | -0.342435201 |
| homeostatic | 9dpa | 34.06550139 | 42.06268776 | 38.06409458 | 0.296460732 |
| homeostatic | 9dpa | 94.76874911 | 110.1743079 | 102.4715285 | 0.204303108 |
| homeostatic | 9dpa | 24.79647676 | 8.313908085 | 16.55519242 | -1.574306301 |
| homeostatic | 9dpa | 138.9782775 | 127.8209644 | 133.3996209 | -0.124101281 |
| homeostatic | 9dpa | 251.759377 | 205.8446383 | 228.8020077 | -0.286678667 |
| homeostatic | 9dpa | 17.70830582 | 31.79512621 | 24.75171601 | 0.836555497 |
| homeostatic | 9dpa | 184.5176081 | 152.5034593 | 168.5105337 | -0.270672549 |
| homeostatic | 9dpa | 110.0802563 | 126.2953751 | 118.1878157 | 0.18969745 |
| homeostatic | 9dpa | 129.0532866 | 59.46877838 | 94.26103249 | -1.116822905 |
| homeostatic | 9dpa | 153.6817765 | 121.9288406 | 137.8053085 | -0.339121645 |
| homeostatic | 9dpa | 53.48040523 | 34.14763403 | 43.81401963 | -0.649624391 |
| homeostatic | 9dpa | 39.95287575 | 26.67341236 | 33.31314405 | -0.59457674 |
| homeostatic | 9dpa | 47.26619834 | 38.39749615 | 42.83184725 | -0.294381079 |
| homeostatic | 9dpa | 69.6901912 | 54.97407721 | 62.33213421 | -0.339474751 |

| | | | | | |
|---|---|---|---|---|---|
| homeostatic | 9dpa | 28.54783103 | 45.97354826 | 37.26068965 | 0.679352151 |
| homeostatic | 9dpa | 2071.594631 | 2186.448719 | 2129.021675 | 0.077826097 |
| homeostatic | 9dpa | 112.6951415 | 141.4787567 | 127.0869491 | 0.324201201 |
| homeostatic | 9dpa | 229.5314085 | 309.9117881 | 269.7215983 | 0.433018969 |
| homeostatic | 9dpa | 452.1881349 | 408.9433327 | 430.5657338 | -0.141754475 |
| homeostatic | 9dpa | 113.3282195 | 103.3610124 | 108.3446159 | -0.134690061 |
| homeostatic | 9dpa | 1069.9975 | 1168.147196 | 1119.072348 | 0.128272807 |
| homeostatic | 9dpa | 2.858143708 | 30.19172708 | 16.5249354 | 3.400741509 |
| homeostatic | 9dpa | 411.4118218 | 652.4179569 | 531.9148893 | 0.665657071 |
| homeostatic | 9dpa | 18.59728275 | 38.47417008 | 28.53572642 | 1.05190169 |
| homeostatic | 9dpa | 31.20136859 | 55.07072417 | 43.13604638 | 0.815724309 |
| homeostatic | 9dpa | 97.88266904 | 56.21508864 | 77.04887884 | -0.805668836 |
| homeostatic | 9dpa | 37.74654681 | 30.66931637 | 34.20793159 | -0.284339008 |
| homeostatic | 9dpa | 562.741332 | 522.4882121 | 542.614772 | -0.108951505 |
| homeostatic | 9dpa | 52.68815677 | 40.01726228 | 46.35270952 | -0.402779676 |
| homeostatic | 9dpa | 612.2167433 | 531.1157892 | 571.6662663 | -0.206077949 |
| homeostatic | 9dpa | 71.14257251 | 16.57380233 | 43.85818742 | -2.105789459 |
| homeostatic | 9dpa | 192.0901404 | 161.2078886 | 176.6490145 | -0.248487693 |
| homeostatic | 9dpa | 56.05365256 | 66.89060589 | 61.47212923 | 0.259416659 |
| homeostatic | 9dpa | 29.4444512 | 16.06425442 | 22.75435281 | -0.886810599 |
| homeostatic | 9dpa | 170.5859019 | 325.9503551 | 248.2681285 | 0.934389152 |
| homeostatic | 9dpa | 26160.81 | 27100.97254 | 26630.89127 | 0.051012883 |
| homeostatic | 9dpa | 30.6605266 | 7.403459694 | 19.03199315 | -2.051865103 |
| homeostatic | 9dpa | 13.25139356 | 82.21715386 | 47.73427371 | 2.633294592 |
| homeostatic | 9dpa | 10.51462417 | 23.96793631 | 17.24128024 | 1.196215193 |
| homeostatic | 9dpa | 452.3203101 | 407.6354432 | 429.9778766 | -0.153076994 |
| homeostatic | 9dpa | 80.89370095 | 57.00846794 | 68.95108445 | -0.504381122 |
| homeostatic | 9dpa | 279.4473869 | 332.4702499 | 305.9588184 | 0.250983146 |
| homeostatic | 9dpa | 14.005337 | 45.78359326 | 29.89446513 | 1.711105556 |
| homeostatic | 9dpa | 83.20972673 | 61.33194985 | 72.27083829 | -0.441353897 |
| homeostatic | 9dpa | 23.92574811 | 11.98285477 | 17.95430144 | -1.008354557 |
| homeostatic | 9dpa | 11.78535141 | 54.31111704 | 33.04823423 | 2.205494872 |
| homeostatic | 9dpa | 96.92466791 | 86.71999279 | 91.82233035 | -0.16390233 |
| homeostatic | 9dpa | 1009.234795 | 1194.544181 | 1101.889488 | 0.242029934 |
| homeostatic | 9dpa | 32.03466152 | 5.175964338 | 18.60531293 | -2.616388715 |
| homeostatic | 9dpa | 15.70392518 | 46.87291093 | 31.28841806 | 1.581137931 |
| homeostatic | 9dpa | 36.78191751 | 52.88370076 | 44.83280913 | 0.52033847 |
| homeostatic | 9dpa | 25.52444807 | 37.67683865 | 31.60064336 | 0.566359257 |
| homeostatic | 9dpa | 497.5216858 | 437.2911523 | 467.406419 | -0.185148848 |
| homeostatic | 9dpa | 166.1253102 | 252.0661423 | 209.0957263 | 0.60017586 |
| homeostatic | 9dpa | 44.40782832 | 37.04372933 | 40.72577883 | -0.270995588 |
| homeostatic | 9dpa | 51.0339008 | 41.01362516 | 46.02376298 | -0.314465516 |
| homeostatic | 9dpa | 95.80667359 | 29.79253253 | 62.79960306 | -1.685360056 |
| homeostatic | 9dpa | 78.99154665 | 53.49217048 | 66.24185856 | -0.565193278 |
| homeostatic | 9dpa | 459.9054629 | 493.8290608 | 476.8672618 | 0.105001499 |

| | | | | | |
|---|---|---|---|---|---|
| homeostatic | 9dpa | 41.80350727 | 48.43556594 | 45.11953661 | 0.21487516 |
| homeostatic | 9dpa | 34.15105663 | 99.80165845 | 66.97635754 | 1.547536355 |
| homeostatic | 9dpa | 130.4023898 | 57.03203783 | 93.71721384 | -1.191468858 |
| homeostatic | 9dpa | 70.96684972 | 87.30189276 | 79.13437124 | 0.301523595 |
| homeostatic | 9dpa | 134.1572568 | 113.1170861 | 123.6371715 | -0.24035159 |
| homeostatic | 9dpa | 122.9139078 | 12.18856118 | 67.55123449 | -3.330479634 |
| homeostatic | 9dpa | 43.08930298 | 95.93424231 | 69.51177265 | 1.15462369 |
| homeostatic | 9dpa | 86.00637879 | 65.22430872 | 75.61534376 | -0.400382843 |
| homeostatic | 9dpa | 38.81761059 | 17.91290593 | 28.36525826 | -1.122298797 |
| homeostatic | 9dpa | 1488.862111 | 1292.112226 | 1390.487168 | -0.20564586 |
| homeostatic | 9dpa | 71.55651107 | 7.179563436 | 39.36803725 | -3.31112738 |
| homeostatic | 9dpa | 81.40316767 | 94.51372801 | 87.95844784 | 0.208703043 |
| homeostatic | 9dpa | 319.9602218 | 450.5945141 | 385.277368 | 0.493066818 |
| homeostatic | 9dpa | 32.28617656 | 97.81190345 | 65.04904 | 1.596947094 |
| homeostatic | 9dpa | 137.330187 | 104.6088906 | 120.9695388 | -0.388986239 |
| homeostatic | 9dpa | 116.4536157 | 97.90036337 | 107.1769895 | -0.248259335 |
| homeostatic | 9dpa | 246.9725433 | 327.3190264 | 287.1457848 | 0.406857883 |
| homeostatic | 9dpa | 147.8652483 | 106.2331453 | 127.0491968 | -0.476583874 |
| homeostatic | 9dpa | 39.19255743 | 46.82536541 | 43.00896142 | 0.258782202 |
| homeostatic | 9dpa | 85.18563387 | 181.1968683 | 133.1912511 | 1.089543079 |
| homeostatic | 9dpa | 48.87170749 | 37.76583177 | 43.31876963 | -0.367720912 |
| homeostatic | 9dpa | 302.973113 | 193.5059644 | 248.2395387 | -0.645705918 |
| homeostatic | 9dpa | 39.41830104 | 55.09821776 | 47.2582594 | 0.486695219 |
| homeostatic | 9dpa | 5051.602045 | 5553.494036 | 5302.548041 | 0.136773089 |
| homeostatic | 9dpa | 44.04118021 | 51.47593592 | 47.75855807 | 0.239623162 |
| homeostatic | 9dpa | 660.344569 | 819.0467539 | 739.6956614 | 0.309854313 |
| homeostatic | 9dpa | 91.20446317 | 200.4422449 | 145.8233541 | 1.135512913 |
| homeostatic | 9dpa | 409.304398 | 372.5521805 | 390.9282892 | -0.135966484 |
| homeostatic | 9dpa | 7663.150417 | 6740.748807 | 7201.949612 | -0.184789582 |
| homeostatic | 9dpa | 189.534486 | 120.3844937 | 154.9594899 | -0.655051715 |
| homeostatic | 9dpa | 170.1060713 | 157.3250612 | 163.7155663 | -0.125396384 |
| homeostatic | 9dpa | 75.96099014 | 43.99645711 | 59.97872363 | -0.792477018 |
| homeostatic | 9dpa | 1917.513108 | 2288.695892 | 2103.1045 | 0.254963176 |
| homeostatic | 9dpa | 152.2577409 | 134.8295177 | 143.5436293 | -0.174525967 |
| homeostatic | 9dpa | 49.18926827 | 104.2925118 | 76.74089003 | 1.084852794 |
| homeostatic | 9dpa | 40.59779579 | 33.3848483 | 36.99132204 | -0.28697688 |
| homeostatic | 9dpa | 18.92704273 | 40.2459059 | 29.58647431 | 1.091360919 |
| homeostatic | 9dpa | 104.8667118 | 159.659707 | 132.2632094 | 0.605062066 |
| homeostatic | 9dpa | 132.7262296 | 41.35978738 | 87.0430085 | -1.678456717 |
| homeostatic | 9dpa | 37.92816963 | 80.79950186 | 59.36383574 | 1.092689063 |
| homeostatic | 9dpa | 34.21350632 | 69.70716465 | 51.96033549 | 1.026002987 |
| homeostatic | 9dpa | 102.6419524 | 67.72763279 | 85.18479258 | -0.600428308 |
| homeostatic | 9dpa | 118.4912753 | 100.2521338 | 109.3717045 | -0.242892496 |
| homeostatic | 9dpa | 97.04823451 | 109.4250892 | 103.2366619 | 0.174761845 |
| homeostatic | 9dpa | 603.7880026 | 658.4082651 | 631.0981338 | 0.121876259 |

| | | | | | |
|---|---|---|---|---|---|
| homeostatic | 9dpa | 555.0664812 | 700.9995744 | 628.0330278 | 0.338364088 |
| homeostatic | 9dpa | 150.4488183 | 133.7297625 | 142.0892904 | -0.167806835 |
| homeostatic | 9dpa | 24.85784325 | 41.60966254 | 33.23375289 | 0.748559191 |
| homeostatic | 9dpa | 289.8593508 | 319.8441383 | 304.8517445 | 0.143106981 |
| homeostatic | 9dpa | 50.31008082 | 16.23318696 | 33.27163389 | -1.632750733 |
| homeostatic | 9dpa | 192.9072217 | 261.0692136 | 226.9882176 | 0.438005072 |
| homeostatic | 9dpa | 569.6964855 | 609.94236 | 589.8194228 | 0.095219757 |
| homeostatic | 9dpa | 28.24366605 | 37.7561861 | 32.99992607 | 0.429594179 |
| homeostatic | 9dpa | 29.22395519 | 20.54252012 | 24.88323766 | -0.504186327 |
| homeostatic | 9dpa | 144.3296007 | 104.0143284 | 124.1719646 | -0.473890074 |
| homeostatic | 9dpa | 152.5422225 | 116.298181 | 134.4202018 | -0.391546694 |
| homeostatic | 9dpa | 4045.191454 | 4502.749571 | 4273.970512 | 0.154752751 |
| homeostatic | 9dpa | 19.96288741 | 41.11370424 | 30.53829582 | 1.044267846 |
| homeostatic | 9dpa | 59.06387965 | 68.40112568 | 63.73250267 | 0.217843061 |
| homeostatic | 9dpa | 59.75874103 | 49.76246326 | 54.76060214 | -0.262502499 |
| homeostatic | 9dpa | 745.0013308 | 684.2449109 | 714.6231208 | -0.123262912 |
| homeostatic | 9dpa | 864.392805 | 962.9040592 | 913.6484321 | 0.156209352 |
| homeostatic | 9dpa | 63.22070555 | 29.12517852 | 46.17294203 | -1.121872998 |
| homeostatic | 9dpa | 25.47673276 | 57.91074249 | 41.69373763 | 1.187819094 |
| homeostatic | 9dpa | 41.75280559 | 25.61377175 | 33.68328867 | -0.70349901 |
| homeostatic | 9dpa | 116.3051086 | 132.4970849 | 124.4010967 | 0.182970066 |
| homeostatic | 9dpa | 1013.740989 | 946.2411824 | 979.9910856 | -0.100235375 |
| homeostatic | 9dpa | 41.9392659 | 19.34960889 | 30.64443739 | -1.115446772 |
| homeostatic | 9dpa | 27.87433825 | 15.44888112 | 21.66160968 | -0.847111933 |
| homeostatic | 9dpa | 553.6532174 | 603.7084878 | 578.6808526 | 0.125791746 |
| homeostatic | 9dpa | 78.42658398 | 32.94042584 | 55.68350491 | -1.250834354 |
| homeostatic | 9dpa | 78.67118473 | 66.84718559 | 72.75918516 | -0.230215773 |
| homeostatic | 9dpa | 101.4794131 | 16.30065997 | 58.89003653 | -2.638105807 |
| homeostatic | 9dpa | 294.7485939 | 315.1951167 | 304.9718553 | 0.09302854 |
| homeostatic | 9dpa | 8.574431124 | 33.96885848 | 21.2716448 | 1.985868103 |
| homeostatic | 9dpa | 58.99452522 | 48.84364215 | 53.91908368 | -0.273227795 |
| homeostatic | 9dpa | 80.81148678 | 68.96805789 | 74.88977233 | -0.219930021 |
| homeostatic | 9dpa | 15004.18709 | 16461.76019 | 15732.97364 | 0.133750257 |
| homeostatic | 9dpa | 39.08579879 | 49.61218397 | 44.34899138 | 0.327895091 |
| homeostatic | 9dpa | 47.41094968 | 26.89048002 | 37.15071485 | -0.820160834 |
| homeostatic | 9dpa | 146.9621458 | 116.4118734 | 131.6870096 | -0.337999552 |
| homeostatic | 9dpa | 682.8862424 | 470.7048386 | 576.7955405 | -0.53703569 |
| homeostatic | 9dpa | 37.09309892 | 52.65465581 | 44.87387736 | 0.499222544 |
| homeostatic | 9dpa | 517.0600162 | 591.9028258 | 554.481421 | 0.197253973 |
| homeostatic | 9dpa | 9451.503653 | 11468.01263 | 10459.75814 | 0.278928597 |
| homeostatic | 9dpa | 58.96679852 | 44.27601854 | 51.62140853 | -0.405250358 |
| homeostatic | 9dpa | 14832.64978 | 13356.52908 | 14094.58943 | -0.151330116 |
| homeostatic | 9dpa | 77.21732617 | 124.5987525 | 100.9080393 | 0.690152657 |
| homeostatic | 9dpa | 48.26593117 | 63.48677105 | 55.87635111 | 0.399345058 |
| homeostatic | 9dpa | 80.16169652 | 53.93229784 | 67.04699718 | -0.565411318 |

| | | | | | |
|---|---|---|---|---|---|
| homeostatic | 9dpa | 66.46104405 | 54.3568387 | 60.40894138 | -0.291503967 |
| homeostatic | 9dpa | 43.47279433 | 28.51746305 | 35.99512869 | -0.608353681 |
| homeostatic | 9dpa | 92.35149741 | 14.97431219 | 53.6629048 | -2.628543 |
| homeostatic | 9dpa | 230.3664426 | 174.350687 | 202.3585648 | -0.401405852 |
| homeostatic | 9dpa | 46.50205695 | 56.71785009 | 51.60995352 | 0.28061666 |
| homeostatic | 9dpa | 97.55636378 | 63.84487988 | 80.70062183 | -0.61252745 |
| homeostatic | 9dpa | 71.40842989 | 61.14738174 | 66.27790582 | -0.236899487 |
| homeostatic | 9dpa | 69.00006192 | 99.68275368 | 84.3414078 | 0.533423673 |
| homeostatic | 9dpa | 52.15650755 | 42.3989834 | 47.27774547 | -0.310256261 |
| homeostatic | 9dpa | 43.66714714 | 33.6429168 | 38.65503197 | -0.365359648 |
| homeostatic | 9dpa | 21.67787257 | 32.25861171 | 26.96824214 | 0.559352527 |
| homeostatic | 9dpa | 217.2495825 | 239.6294964 | 228.4395394 | 0.132282104 |
| homeostatic | 9dpa | 78.66685283 | 67.14247598 | 72.90466441 | -0.233577962 |
| homeostatic | 9dpa | 158.8101857 | 133.9441548 | 146.3771702 | -0.238439515 |
| homeostatic | 9dpa | 25.92487826 | 17.50363909 | 21.71425868 | -0.566052206 |
| homeostatic | 9dpa | 92.83016227 | 15.22854103 | 54.02935165 | -2.608753696 |
| homeostatic | 9dpa | 36.52368853 | 79.88533365 | 58.20451109 | 1.127397545 |
| homeostatic | 9dpa | 12.24093816 | 34.32344439 | 23.28219127 | 1.480734995 |
| homeostatic | 9dpa | 79.80587381 | 122.4386685 | 101.1222712 | 0.615381848 |
| homeostatic | 9dpa | 74.34811585 | 12.28455534 | 43.3163356 | -2.597212028 |
| homeostatic | 9dpa | 126.427282 | 92.50834236 | 109.4678122 | -0.450188374 |
| homeostatic | 9dpa | 252.7749195 | 280.1550984 | 266.465009 | 0.151478134 |
| homeostatic | 9dpa | 61.31919838 | 50.42706414 | 55.87313126 | -0.266187467 |
| homeostatic | 9dpa | 98.73078578 | 140.706459 | 119.7186224 | 0.513284562 |
| homeostatic | 9dpa | 61.83045817 | 85.94601502 | 73.8882366 | 0.470245083 |
| homeostatic | 9dpa | 281.6831146 | 304.5343973 | 293.108756 | 0.117091178 |
| homeostatic | 9dpa | 40.83304407 | 66.95006704 | 53.89155555 | 0.71352658 |
| homeostatic | 9dpa | 45.19547896 | 37.85956673 | 41.52752285 | -0.245024425 |
| homeostatic | 9dpa | 327.0601615 | 294.8982099 | 310.9791857 | -0.146066903 |
| homeostatic | 9dpa | 54.22581375 | 62.60450613 | 58.41515994 | 0.199039046 |
| homeostatic | 9dpa | 155.7978809 | 190.4663134 | 173.1320971 | 0.288003526 |
| homeostatic | 9dpa | 138.4599289 | 45.70459295 | 92.08226094 | -1.597080594 |
| homeostatic | 9dpa | 2705.76086 | 1982.482141 | 2344.121501 | -0.448770719 |
| homeostatic | 9dpa | 2.77334327 | 28.50469263 | 15.63901795 | 3.365267303 |
| homeostatic | 9dpa | 255.0804688 | 229.9550531 | 242.517761 | -0.154616848 |
| homeostatic | 9dpa | 43.15077827 | 32.41900108 | 37.78488967 | -0.420025397 |
| homeostatic | 9dpa | 170.3655988 | 212.8028836 | 191.5842412 | 0.322634609 |
| homeostatic | 9dpa | 556.3940929 | 474.6527923 | 515.5234426 | -0.22905431 |
| homeostatic | 9dpa | 112.5330721 | 78.63900507 | 95.58603858 | -0.52179174 |
| homeostatic | 9dpa | 445.3531312 | 153.6783017 | 299.5157165 | -1.534083788 |
| homeostatic | 9dpa | 164.1838272 | 52.26346054 | 108.2236439 | -1.651154024 |
| homeostatic | 9dpa | 52.75836101 | 17.47758254 | 35.11797178 | -1.599267005 |
| homeostatic | 9dpa | 107.3676479 | 148.6951611 | 128.0314045 | 0.467670117 |
| homeostatic | 9dpa | 95.43782487 | 110.1596397 | 102.7987323 | 0.213504907 |
| homeostatic | 9dpa | 49.94495155 | 29.03974543 | 39.49234849 | -0.795703935 |

| | | | | | |
|---|---|---|---|---|---|
| homeostatic | 9dpa | 876.6094694 | 804.6342063 | 840.6218379 | -0.125156874 |
| homeostatic | 9dpa | 220.846446 | 266.0999655 | 243.4732057 | 0.266948355 |
| homeostatic | 9dpa | 71.49192177 | 92.81922006 | 82.15557092 | 0.371804004 |
| homeostatic | 9dpa | 747.4914116 | 839.98258 | 793.7369958 | 0.169990396 |
| homeostatic | 9dpa | 228.1228945 | 166.812529 | 197.4677117 | -0.450326931 |
| homeostatic | 9dpa | 7313.572541 | 7739.041021 | 7526.306781 | 0.082053306 |
| homeostatic | 9dpa | 68.36146608 | 22.74573005 | 45.55359807 | -1.586525899 |
| homeostatic | 9dpa | 1278.07518 | 1180.118448 | 1229.096814 | -0.115548151 |
| homeostatic | 9dpa | 53.15311426 | 114.0424624 | 83.59778831 | 1.101062384 |
| homeostatic | 9dpa | 790.5909974 | 1048.901292 | 919.7461445 | 0.407831328 |
| homeostatic | 9dpa | 32.43163679 | 98.40586118 | 65.41874898 | 1.601256116 |
| homeostatic | 9dpa | 22765.32252 | 25241.85855 | 24003.59054 | 0.149050993 |
| homeostatic | 9dpa | 91.44810789 | 22.00307098 | 56.72558944 | -2.059697995 |
| homeostatic | 9dpa | 66.74819973 | 128.813226 | 97.78071288 | 0.949792334 |
| homeostatic | 9dpa | 66.74819973 | 128.813226 | 97.78071288 | 0.949792334 |
| homeostatic | 9dpa | 58.40928339 | 134.9693502 | 96.68931679 | 1.208389466 |
| homeostatic | 9dpa | 44.76644558 | 36.31810523 | 40.5422754 | -0.308950472 |
| homeostatic | 9dpa | 5.007846692 | 31.31773649 | 18.16279159 | 2.647228828 |
| homeostatic | 9dpa | 36.06992254 | 76.85863387 | 56.46427821 | 1.088914951 |
| homeostatic | 9dpa | 247.3981016 | 192.7812983 | 220.0896999 | -0.360842696 |
| homeostatic | 9dpa | 15.98784151 | 29.50757475 | 22.74770813 | 0.880395801 |
| homeostatic | 9dpa | 3.156988448 | 32.3978749 | 17.77743168 | 3.352937752 |
| homeostatic | 9dpa | 74.71560896 | 12.43664184 | 43.5761254 | -2.587844466 |
| homeostatic | 9dpa | 355.3636067 | 401.7779785 | 378.5707926 | 0.172335436 |
| homeostatic | 9dpa | 89.84471057 | 133.6086763 | 111.7266934 | 0.570956805 |
| homeostatic | 9dpa | 118.9096935 | 131.202725 | 125.0562093 | 0.150035303 |
| homeostatic | 9dpa | 150.11592 | 211.7373659 | 180.9266429 | 0.497115989 |
| homeostatic | 9dpa | 168.6697682 | 123.2207746 | 145.9452714 | -0.452222515 |
| homeostatic | 9dpa | 82.11505097 | 12.90395031 | 47.50950064 | -2.669548356 |
| homeostatic | 9dpa | 47.35416105 | 73.96611285 | 60.66013695 | 0.643774751 |
| homeostatic | 9dpa | 213.912896 | 199.7975349 | 206.8552155 | -0.101614043 |
| homeostatic | 9dpa | 134.7487022 | 175.4642209 | 155.1064616 | 0.383958078 |
| homeostatic | 9dpa | 18.59634933 | 54.76148844 | 36.67891889 | 1.559488386 |
| homeostatic | 9dpa | 507.2809064 | 583.6092442 | 545.4450753 | 0.204020573 |
| homeostatic | 9dpa | 32.94534127 | 23.10027366 | 28.02280746 | -0.51224852 |
| homeostatic | 9dpa | 28.29991911 | 38.3188963 | 33.3094077 | 0.431685749 |
| homeostatic | 9dpa | 56.05025239 | 17.77627562 | 36.913264 | -1.660532084 |
| homeostatic | 9dpa | 111.1284656 | 161.1964038 | 136.1624347 | 0.538692984 |
| homeostatic | 9dpa | 160.0200652 | 190.9428176 | 175.4814414 | 0.260651852 |
| homeostatic | 9dpa | 63.2410109 | 77.55588535 | 70.39844813 | 0.301209654 |
| homeostatic | 9dpa | 294.7908126 | 274.1065046 | 284.4486586 | -0.10473314 |
| homeostatic | 9dpa | 14.31714852 | 31.11497601 | 22.71606227 | 1.116735593 |
| homeostatic | 9dpa | 69.5617407 | 55.92065616 | 62.74119843 | -0.304424137 |
| homeostatic | 9dpa | 62.35273343 | 96.0828345 | 79.21778396 | 0.619323655 |
| homeostatic | 9dpa | 269.8119855 | 309.6130615 | 289.7125235 | 0.195953639 |

| | | | | | |
|---|---|---|---|---|---|
| homeostatic | 9dpa | 45.85255816 | 61.49002048 | 53.67128932 | 0.419315163 |
| homeostatic | 9dpa | 56.7028478 | 71.76569252 | 64.23427016 | 0.339542664 |
| homeostatic | 9dpa | 324.8310912 | 419.9781656 | 372.4046284 | 0.370295054 |
| homeostatic | 9dpa | 58.83456706 | 44.7867152 | 51.81064113 | -0.395341019 |
| homeostatic | 9dpa | 154.4159524 | 88.8641092 | 121.6400308 | -0.795358697 |
| homeostatic | 9dpa | 694.349922 | 756.5653141 | 725.457618 | 0.126410224 |
| homeostatic | 9dpa | 78.32124797 | 12.52952653 | 45.42538725 | -2.648762157 |
| homeostatic | 9dpa | 29.54317463 | 4.842031154 | 17.19260289 | -2.595121826 |
| homeostatic | 9dpa | 28.71065363 | 34.97952698 | 31.84509031 | 0.268951173 |
| homeostatic | 9dpa | 6.120701513 | 36.2814776 | 21.20108956 | 2.570385908 |
| homeostatic | 9dpa | 1618.579379 | 1724.162799 | 1671.371089 | 0.091672152 |
| homeostatic | 9dpa | 229.7136644 | 180.4171761 | 205.0654203 | -0.348449223 |
| homeostatic | 9dpa | 268.0001457 | 186.4007194 | 227.2004325 | -0.524550289 |
| homeostatic | 9dpa | 115.2720022 | 37.50734894 | 76.38967558 | -1.620147523 |
| homeostatic | 9dpa | 34.38624699 | 5.500767745 | 19.94350737 | -2.654756589 |
| homeostatic | 9dpa | 426.5886337 | 509.4522721 | 468.0204529 | 0.254648039 |
| homeostatic | 9dpa | 728.7710419 | 674.5108169 | 701.6409294 | -0.109346637 |
| homeostatic | 9dpa | 35.26100592 | 29.04450057 | 32.15275325 | -0.296763806 |
| homeostatic | 9dpa | 49.3609139 | 32.8958023 | 41.1283581 | -0.57570375 |
| homeostatic | 9dpa | 29.15783134 | 46.06486264 | 37.61134699 | 0.662198615 |
| homeostatic | 9dpa | 6.666576385 | 28.95226221 | 17.8094193 | 2.120361938 |
| homeostatic | 9dpa | 4.437349231 | 27.20476426 | 15.82105674 | 2.619194347 |
| homeostatic | 9dpa | 195.8231466 | 160.8235494 | 178.323348 | -0.283814657 |
| homeostatic | 9dpa | 97.96809824 | 32.27829824 | 65.12319824 | -1.597065802 |
| homeostatic | 9dpa | 30.35033596 | 72.34411594 | 51.34722595 | 1.252997568 |
| homeostatic | 9dpa | 28.38056516 | 19.97040656 | 24.17548586 | -0.52061496 |
| homeostatic | 9dpa | 96.432174 | 140.7734166 | 118.6027953 | 0.548735455 |
| homeostatic | 9dpa | 54.74872348 | 43.26959835 | 49.00916091 | -0.334403007 |
| homeostatic | 9dpa | 239.0039607 | 161.4702957 | 200.2371282 | -0.5673844 |
| homeostatic | 9dpa | 280.5630786 | 257.2718028 | 268.9174407 | -0.127525961 |
| homeostatic | 9dpa | 81.65141093 | 61.02320371 | 71.33730732 | -0.417507637 |
| homeostatic | 9dpa | 64.97646603 | 15.41959727 | 40.19803165 | -2.071726541 |
| homeostatic | 9dpa | 42.93584782 | 36.42697388 | 39.68141085 | -0.238788153 |
| homeostatic | 9dpa | 126.8962802 | 110.5452437 | 118.7207619 | -0.205860896 |
| homeostatic | 9dpa | 972.9540671 | 1063.555576 | 1018.254822 | 0.127596406 |
| homeostatic | 9dpa | 592.9177704 | 528.1200469 | 560.5189087 | -0.164504124 |
| homeostatic | 9dpa | 97.90005414 | 87.1682364 | 92.53414527 | -0.161015925 |
| homeostatic | 9dpa | 47.50162035 | 107.7813829 | 77.64150161 | 1.180360039 |
| homeostatic | 9dpa | 299.2517143 | 215.832525 | 257.5421196 | -0.470087679 |
| homeostatic | 9dpa | 804.2590172 | 726.8337077 | 765.5463625 | -0.148090553 |
| homeostatic | 9dpa | 215.2947173 | 191.4887908 | 203.391754 | -0.17082654 |
| homeostatic | 9dpa | 825.1293448 | 762.4430215 | 793.7861831 | -0.116349965 |
| homeostatic | 9dpa | 55.10436314 | 115.1504164 | 85.12738975 | 1.064037172 |
| homeostatic | 9dpa | 302.0190753 | 253.3722873 | 277.6956813 | -0.252351691 |
| homeostatic | 9dpa | 54.74126604 | 44.65257972 | 49.69692288 | -0.292838615 |

| | | | | | |
|---|---|---|---|---|---|
| homeostatic | 9dpa | 75.98241665 | 35.34382598 | 55.66312132 | -1.101973306 |
| homeostatic | 9dpa | 72.18529556 | 33.42351881 | 52.80440718 | -1.106448456 |
| homeostatic | 9dpa | 136.1234604 | 110.7719422 | 123.4477013 | -0.297930721 |
| homeostatic | 9dpa | 194.3845117 | 231.9691683 | 213.17684 | 0.256923283 |
| homeostatic | 9dpa | 118.3729232 | 158.8254091 | 138.5991661 | 0.422548234 |
| homeostatic | 9dpa | 70.48635303 | 85.33049263 | 77.90842283 | 0.27607668 |
| homeostatic | 9dpa | 52.63752797 | 42.71876642 | 47.6781472 | -0.291648316 |
| homeostatic | 9dpa | 4.157299939 | 25.34304855 | 14.75017425 | 2.608385825 |
| homeostatic | 9dpa | 25.61591499 | 4.174164788 | 14.89503989 | -2.601925467 |
| homeostatic | 9dpa | 68.12476113 | 92.23804799 | 80.18140456 | 0.435899932 |
| homeostatic | 9dpa | 27.28056967 | 9.226430923 | 18.2535003 | -1.567807944 |
| homeostatic | 9dpa | 78.7870155 | 60.39845463 | 69.59273506 | -0.384092146 |
| homeostatic | 9dpa | 53.05893831 | 28.41149663 | 40.73521747 | -0.905407971 |
| homeostatic | 9dpa | 137.0710249 | 102.9660541 | 120.0185395 | -0.413533088 |
| homeostatic | 9dpa | 124.3754887 | 109.3661618 | 116.8708252 | -0.187904615 |
| homeostatic | 9dpa | 101.8740609 | 135.6205922 | 118.7473265 | 0.409866559 |
| homeostatic | 9dpa | 45.72711376 | 7.614270513 | 26.67069214 | -2.587860251 |
| homeostatic | 9dpa | 196.6894624 | 166.1074965 | 181.3984794 | -0.241828429 |
| homeostatic | 9dpa | 40.34439047 | 31.65672147 | 36.00055597 | -0.341445943 |
| homeostatic | 9dpa | 36.14267996 | 56.75663281 | 46.44965639 | 0.64708351 |
| homeostatic | 9dpa | 195.1240668 | 153.4246108 | 174.2743388 | -0.347080427 |
| homeostatic | 9dpa | 188.0066589 | 209.6637804 | 198.8352197 | 0.157368808 |
| homeostatic | 9dpa | 357.9481211 | 295.7692904 | 326.8587058 | -0.278745268 |
| homeostatic | 9dpa | 743.5784729 | 680.9663711 | 712.272422 | -0.12830644 |
| homeostatic | 9dpa | 207.7801281 | 172.2516297 | 190.0158789 | -0.274003048 |
| homeostatic | 9dpa | 1212.076006 | 1367.01749 | 1289.546748 | 0.174973098 |
| homeostatic | 9dpa | 93.46194351 | 15.58550861 | 54.52372606 | -2.588147976 |
| homeostatic | 9dpa | 109.815049 | 89.72470157 | 99.76987531 | -0.302786969 |
| homeostatic | 9dpa | 1177.913504 | 1364.579045 | 1271.246274 | 0.213473382 |
| homeostatic | 9dpa | 66.95023998 | 57.67941504 | 62.31482751 | -0.225180171 |
| homeostatic | 9dpa | 79.92771112 | 177.6824813 | 128.8050962 | 1.151592422 |
| homeostatic | 9dpa | 57.47594735 | 133.3751024 | 95.42552487 | 1.215114015 |
| homeostatic | 9dpa | 5.196624924 | 51.72062249 | 28.45862371 | 3.315676147 |
| homeostatic | 9dpa | 106.2149791 | 118.406255 | 112.310617 | 0.161921461 |
| homeostatic | 9dpa | 11.64804173 | 69.4568306 | 40.55243616 | 2.577412607 |
| homeostatic | 9dpa | 61.13387943 | 87.13137456 | 74.13262699 | 0.509983091 |
| homeostatic | 9dpa | 162.1409703 | 198.9393674 | 180.5401688 | 0.298140721 |
| homeostatic | 9dpa | 50.57179751 | 58.42156335 | 54.49668043 | 0.214018356 |
| homeostatic | 9dpa | 231.248165 | 206.9046323 | 219.0763986 | -0.163988 |
| homeostatic | 9dpa | 340.271098 | 301.4423856 | 320.8567418 | -0.172577864 |
| homeostatic | 9dpa | 88.74023718 | 111.5734599 | 100.1568486 | 0.337397347 |
| homeostatic | 9dpa | 73.05174754 | 110.4266313 | 91.73918944 | 0.593401074 |
| homeostatic | 9dpa | 169.2592075 | 226.6715176 | 197.9653625 | 0.422557067 |
| homeostatic | 9dpa | 511.6719186 | 552.6223837 | 532.1471511 | 0.114320715 |
| homeostatic | 9dpa | 155.436424 | 171.3967948 | 163.4166094 | 0.134531386 |

| | | | | | |
|---|---|---|---|---|---|
| homeostatic | 9dpa | 21.71128564 | 31.90210459 | 26.80669511 | 0.558938235 |
| homeostatic | 9dpa | 46.60417032 | 18.47282181 | 32.53849606 | -1.328071389 |
| homeostatic | 9dpa | 24.04495745 | 7.857778644 | 15.95136805 | -1.611271074 |
| homeostatic | 9dpa | 29.7337841 | 41.01933541 | 35.37655976 | 0.463930442 |
| homeostatic | 9dpa | 47.02920225 | 36.68987448 | 41.85953837 | -0.361144636 |
| homeostatic | 9dpa | 22.45874227 | 48.90856032 | 35.6836513 | 1.118882951 |
| homeostatic | 9dpa | 66.43223598 | 91.88980794 | 79.16102196 | 0.46751948 |
| homeostatic | 9dpa | 247.7711528 | 164.3556845 | 206.0634187 | -0.59462711 |
| homeostatic | 9dpa | 1162.831181 | 1051.633378 | 1107.232279 | -0.143906579 |
| homeostatic | 9dpa | 48.5354566 | 41.41315962 | 44.97430811 | -0.249350999 |
| homeostatic | 9dpa | 37.76867744 | 25.63684346 | 31.70276045 | -0.55519148 |
| homeostatic | 9dpa | 86.2235839 | 111.5307376 | 98.87716074 | 0.368516423 |
| homeostatic | 9dpa | 501.7460165 | 641.1408542 | 571.4434354 | 0.352104978 |
| homeostatic | 9dpa | 18.8603398 | 39.63454821 | 29.247444 | 1.072527342 |
| homeostatic | 9dpa | 55.52865799 | 87.35298956 | 71.44082378 | 0.648285185 |
| homeostatic | 9dpa | 210.7602316 | 94.30656765 | 152.5333996 | -1.159598712 |
| homeostatic | 9dpa | 225.3095691 | 191.1734454 | 208.2415072 | -0.239920111 |
| homeostatic | 9dpa | 11.17274359 | 45.18132134 | 28.17703246 | 2.016027158 |
| homeostatic | 9dpa | 77.68794908 | 57.91374827 | 67.80084867 | -0.414787874 |
| homeostatic | 9dpa | 115.5536601 | 76.3454378 | 95.94954896 | -0.597571953 |
| homeostatic | 9dpa | 36.07074233 | 6.09141641 | 21.08107937 | -2.568152056 |
| homeostatic | 9dpa | 225.3421867 | 167.9284849 | 196.6353358 | -0.427901353 |
| homeostatic | 9dpa | 133.2594941 | 119.044112 | 126.1518031 | -0.165943728 |
| homeostatic | 9dpa | 56.92031371 | 72.51008501 | 64.71519936 | 0.339353143 |
| homeostatic | 9dpa | 46.9104407 | 57.26036802 | 52.08540436 | 0.286216604 |
| homeostatic | 9dpa | 43.79704932 | 51.60571953 | 47.70138443 | 0.244262854 |
| homeostatic | 9dpa | 738.8076409 | 673.3822299 | 706.0949354 | -0.136186887 |
| homeostatic | 9dpa | 176.1960605 | 58.72091775 | 117.4584891 | -1.583647883 |
| homeostatic | 9dpa | 41.85679893 | 10.38571732 | 26.12125813 | -2.006116714 |
| homeostatic | 9dpa | 110.5523023 | 18.36632507 | 64.45931367 | -2.585847897 |
| homeostatic | 9dpa | 5881.457466 | 6660.700419 | 6271.078942 | 0.179607221 |
| homeostatic | 9dpa | 64.10809155 | 6.678663661 | 35.39337761 | -3.25655905 |
| homeostatic | 9dpa | 256.4823481 | 373.3520361 | 314.9171921 | 0.543229639 |
| homeostatic | 9dpa | 522.6925115 | 664.1906293 | 593.4415704 | 0.347303158 |
| homeostatic | 9dpa | 4662.480364 | 5094.79096 | 4878.635662 | 0.128169737 |
| homeostatic | 9dpa | 48.20661562 | 22.74021755 | 35.47341659 | -1.077445137 |
| homeostatic | 9dpa | 22.84577168 | 36.03194957 | 29.43886063 | 0.651767702 |
| homeostatic | 9dpa | 83.82693485 | 36.2690202 | 60.04797753 | -1.20403307 |
| homeostatic | 9dpa | 183.614511 | 89.11166777 | 136.3630894 | -1.043774275 |
| homeostatic | 9dpa | 141.0665281 | 109.0252283 | 125.0458782 | -0.375581769 |
| homeostatic | 9dpa | 42.49016013 | 25.88803132 | 34.18909573 | -0.715114929 |
| homeostatic | 9dpa | 83.3776113 | 14.19216028 | 48.78488579 | -2.549616638 |
| homeostatic | 9dpa | 146.4090005 | 194.5506114 | 170.479806 | 0.411273686 |
| homeostatic | 9dpa | 68.17989667 | 56.79851362 | 62.48920514 | -0.279574203 |
| homeostatic | 9dpa | 594.3441492 | 779.7507013 | 687.0474253 | 0.392515876 |

| | | | | | |
|---|---|---|---|---|---|
| homeostatic | 9dpa | 377.8320884 | 460.1650729 | 418.9985806 | 0.285495545 |
| homeostatic | 9dpa | 219.6114735 | 190.2432309 | 204.9273522 | -0.211820129 |
| homeostatic | 9dpa | 18.18818723 | 107.3420692 | 62.76512823 | 2.561023474 |
| homeostatic | 9dpa | 51.0370898 | 36.85590267 | 43.94649624 | -0.465997431 |
| homeostatic | 9dpa | 50.80176857 | 5.175964338 | 27.98886646 | -3.286782964 |
| homeostatic | 9dpa | 82.59240082 | 57.67350179 | 70.13295131 | -0.513823093 |
| homeostatic | 9dpa | 1706.308079 | 1336.336378 | 1521.322229 | -0.353236848 |
| homeostatic | 9dpa | 518.8550374 | 424.3255799 | 471.5903087 | -0.288663024 |
| homeostatic | 9dpa | 40.17233814 | 31.58996027 | 35.88114921 | -0.362300011 |
| homeostatic | 9dpa | 81.85785627 | 37.10997646 | 59.48391636 | -1.137989864 |
| homeostatic | 9dpa | 247.2021602 | 355.8703798 | 301.53627 | 0.525819708 |
| homeostatic | 9dpa | 106.8402521 | 93.70046381 | 100.2703579 | -0.188935646 |
| homeostatic | 9dpa | 38.21159419 | 58.21120535 | 48.21139977 | 0.601513738 |
| homeostatic | 9dpa | 381.0258374 | 354.7133551 | 367.8695962 | -0.104533199 |
| homeostatic | 9dpa | 121.9656813 | 98.22058731 | 110.0931343 | -0.309052595 |
| homeostatic | 9dpa | 55.20672888 | 119.0971058 | 87.15191735 | 1.107771479 |
| homeostatic | 9dpa | 22.95301773 | 6.987573198 | 14.97029546 | -1.73152573 |
| homeostatic | 9dpa | 759.3026726 | 688.6841316 | 723.9934021 | -0.142305509 |
| homeostatic | 9dpa | 384.4329165 | 328.8056313 | 356.6192739 | -0.226288394 |
| homeostatic | 9dpa | 97.07479924 | 108.5678989 | 102.8213491 | 0.171500358 |
| homeostatic | 9dpa | 3896.127808 | 4102.885405 | 3999.506607 | 0.075130637 |
| homeostatic | 9dpa | 5598.314021 | 4956.60209 | 5277.458056 | -0.175277656 |
| homeostatic | 9dpa | 55.75226271 | 42.95296002 | 49.35261137 | -0.369947068 |
| homeostatic | 9dpa | 44.41840912 | 94.04402077 | 69.23121494 | 1.080786695 |
| homeostatic | 9dpa | 68.51240415 | 100.3782588 | 84.44533147 | 0.554597971 |
| homeostatic | 9dpa | 443.9829808 | 332.5688308 | 388.2759058 | -0.414376017 |
| homeostatic | 9dpa | 53.25505506 | 38.02192386 | 45.63848946 | -0.472293302 |
| homeostatic | 9dpa | 175.4461063 | 58.42734526 | 116.9367258 | -1.585060779 |
| homeostatic | 9dpa | 35.78380596 | 73.40666767 | 54.59523682 | 1.03599482 |
| homeostatic | 9dpa | 11.37070741 | 66.10551452 | 38.73811096 | 2.541172442 |
| homeostatic | 9dpa | 14.2334371 | 26.2245796 | 20.22900835 | 0.878760984 |
| homeostatic | 9dpa | 148.773336 | 173.9193812 | 161.3463586 | 0.230317265 |
| homeostatic | 9dpa | 105.5266001 | 165.4104679 | 135.468534 | 0.6459784 |
| homeostatic | 9dpa | 148.6325544 | 99.04144297 | 123.8369987 | -0.582247793 |
| homeostatic | 9dpa | 746.1029819 | 685.7962821 | 715.949632 | -0.122064011 |
| homeostatic | 9dpa | 348.2910508 | 307.4523153 | 327.871683 | -0.178332755 |
| homeostatic | 9dpa | 187.4826956 | 173.0805885 | 180.2816421 | -0.11525458 |
| homeostatic | 9dpa | 84.0465184 | 94.12273672 | 89.08462756 | 0.163453359 |
| homeostatic | 9dpa | 31.48084599 | 44.9730519 | 38.22694895 | 0.526975674 |
| homeostatic | 9dpa | 152.7394893 | 182.8616881 | 167.8005887 | 0.264411203 |
| homeostatic | 9dpa | 7.617772515 | 22.90214753 | 15.25996002 | 1.582662003 |
| homeostatic | 9dpa | 310.1090737 | 375.0662643 | 342.587669 | 0.272511041 |
| homeostatic | 9dpa | 42.01796409 | 57.09532989 | 49.55664699 | 0.445481514 |
| homeostatic | 9dpa | 1100.567525 | 1236.278852 | 1168.423188 | 0.168102683 |
| homeostatic | 9dpa | 37.43517831 | 121.4712632 | 79.45322078 | 1.697044436 |

| | | | | | |
|---|---|---|---|---|---|
| homeostatic | 9dpa | 89.48406073 | 77.4184465 | 83.45125361 | -0.213816201 |
| homeostatic | 9dpa | 149.4174087 | 72.42583308 | 110.9216209 | -1.045148668 |
| homeostatic | 9dpa | 291.84489 | 316.4976023 | 304.1712462 | 0.113229882 |
| homeostatic | 9dpa | 33.37698428 | 57.70820637 | 45.54259532 | 0.792683783 |
| homeostatic | 9dpa | 35.70955282 | 25.9801619 | 30.84485736 | -0.470778855 |
| homeostatic | 9dpa | 264.4764388 | 241.1021173 | 252.789278 | -0.135680333 |
| homeostatic | 9dpa | 39.28582225 | 50.01272148 | 44.64927187 | 0.353712459 |
| homeostatic | 9dpa | 53.9950197 | 43.71253004 | 48.85377487 | -0.314352586 |
| homeostatic | 9dpa | 48.76163463 | 101.8997751 | 75.33070484 | 1.063451005 |
| homeostatic | 9dpa | 44.67676084 | 53.11964373 | 48.89820228 | 0.239035558 |
| homeostatic | 9dpa | 352.0992104 | 324.1736357 | 338.1364231 | -0.119828852 |
| homeostatic | 9dpa | 136.2114506 | 99.55408618 | 117.8827684 | -0.452366762 |
| homeostatic | 9dpa | 94.22308429 | 74.12530733 | 84.17419581 | -0.346186229 |
| homeostatic | 9dpa | 36.7335211 | 50.49647933 | 43.61500021 | 0.451983801 |
| homeostatic | 9dpa | 44.56474784 | 58.16143328 | 51.36309056 | 0.390021479 |
| homeostatic | 9dpa | 10.19193884 | 40.9345988 | 25.56326882 | 2.003653784 |
| homeostatic | 9dpa | 365.2981862 | 336.2660219 | 350.782104 | -0.123380364 |
| homeostatic | 9dpa | 104.9469731 | 82.3107649 | 93.62886899 | -0.355216738 |
| homeostatic | 9dpa | 2.931489273 | 29.04252345 | 15.98700636 | 3.300960851 |
| homeostatic | 9dpa | 42.25415134 | 14.55132564 | 28.40273849 | -1.540631538 |
| homeostatic | 9dpa | 6.235949909 | 36.20725733 | 21.22160362 | 2.538468065 |
| homeostatic | 9dpa | 118.5635999 | 189.5184057 | 154.0410028 | 0.679394005 |
| homeostatic | 9dpa | 55.4373539 | 39.65888599 | 47.54811995 | -0.48936924 |
| homeostatic | 9dpa | 31.85247006 | 92.72617652 | 62.28932329 | 1.542244041 |
| homeostatic | 9dpa | 45.57122834 | 37.94086059 | 41.75604446 | -0.268574196 |
| homeostatic | 9dpa | 65.39079995 | 28.89490279 | 47.14285137 | -1.174600076 |
| homeostatic | 9dpa | 60383.2517 | 70485.20176 | 65434.22673 | 0.223157718 |
| homeostatic | 9dpa | 38507.8105 | 31394.42549 | 34951.11799 | -0.294641915 |
| homeostatic | 9dpa | 200.3746998 | 171.8647997 | 186.1197497 | -0.227967459 |
| homeostatic | 9dpa | 93.16855779 | 81.01262506 | 87.09059142 | -0.199201821 |
| homeostatic | 9dpa | 308.2707324 | 225.101639 | 266.6861857 | -0.452833607 |
| homeostatic | 9dpa | 48.32720375 | 35.39704969 | 41.86212672 | -0.446453766 |
| homeostatic | 9dpa | 216.043628 | 237.5540349 | 226.7988314 | 0.144474926 |
| homeostatic | 9dpa | 17.40445162 | 72.89124841 | 45.14785002 | 2.065124821 |
| homeostatic | 9dpa | 77.97957405 | 52.92009938 | 65.44983672 | -0.56951721 |
| homeostatic | 9dpa | 164.3639053 | 203.4078808 | 183.8858931 | 0.302495806 |
| homeostatic | 9dpa | 34.08014486 | 47.33142913 | 40.70578699 | 0.464526504 |
| homeostatic | 9dpa | 111.5401786 | 139.1155219 | 125.3278502 | 0.31285211 |
| homeostatic | 9dpa | 42.86475325 | 52.54937278 | 47.70706301 | 0.286804209 |
| homeostatic | 9dpa | 1606.130087 | 1687.130881 | 1646.630484 | 0.070540269 |
| homeostatic | 9dpa | 2950.10384 | 3241.549605 | 3095.826723 | 0.135998094 |
| homeostatic | 9dpa | 927.5023765 | 662.1195039 | 794.8109402 | -0.486516295 |
| homeostatic | 9dpa | 14027.03288 | 12944.21179 | 13485.62233 | -0.115807733 |
| homeostatic | 9dpa | 143.6655906 | 116.1831479 | 129.9243692 | -0.309502933 |
| homeostatic | 9dpa | 8.624624859 | 49.78578792 | 29.20520639 | 2.53148321 |

| | | | | | |
|---|---|---|---|---|---|
| homeostatic | 9dpa | 48.1070137 | 41.62326727 | 44.86514049 | -0.210055702 |
| homeostatic | 9dpa | 146.809908 | 165.8585711 | 156.3342395 | 0.173790607 |
| homeostatic | 9dpa | 71.93956916 | 48.8244975 | 60.38203333 | -0.554957016 |
| homeostatic | 9dpa | 29.77255268 | 36.83843354 | 33.30549311 | 0.317023264 |
| homeostatic | 9dpa | 1763.406433 | 1947.427247 | 1855.41684 | 0.144138893 |
| homeostatic | 9dpa | 123.3385129 | 96.53711932 | 109.9378161 | -0.346172578 |
| homeostatic | 9dpa | 44.4556356 | 58.29138 | 51.3735078 | 0.378718607 |
| homeostatic | 9dpa | 1116.101195 | 1168.222952 | 1142.162073 | 0.067911624 |
| homeostatic | 9dpa | 7325.857379 | 8152.298876 | 7739.078128 | 0.154457165 |
| homeostatic | 9dpa | 117.6309088 | 95.6517134 | 106.6413111 | -0.292449033 |
| homeostatic | 9dpa | 59.91996724 | 97.34838821 | 78.63417773 | 0.698983095 |
| homeostatic | 9dpa | 158.1389571 | 95.90877562 | 127.0238664 | -0.720225798 |
| homeostatic | 9dpa | 47.47694708 | 11.90165582 | 29.68930145 | -1.990130638 |
| homeostatic | 9dpa | 341.5681486 | 391.4732733 | 366.520711 | 0.198363698 |
| homeostatic | 9dpa | 139.5922641 | 128.6167769 | 134.1045205 | -0.118944331 |
| homeostatic | 9dpa | 811.0154444 | 677.8042647 | 744.4098546 | -0.259170937 |
| homeostatic | 9dpa | 396.9571776 | 346.6542684 | 371.805723 | -0.195488133 |
| homeostatic | 9dpa | 28.98805578 | 69.26958365 | 49.12881971 | 1.255974506 |
| homeostatic | 9dpa | 28.98805578 | 69.26958365 | 49.12881971 | 1.255974506 |
| homeostatic | 9dpa | 28.98805578 | 69.26958365 | 49.12881971 | 1.255974506 |
| homeostatic | 9dpa | 54.94086451 | 83.7031561 | 69.3220103 | 0.604323316 |
| homeostatic | 9dpa | 42.76392395 | 35.49415552 | 39.12903974 | -0.250639234 |
| homeostatic | 9dpa | 371.3525457 | 305.813235 | 338.5828904 | -0.279494897 |
| homeostatic | 9dpa | 5.286060397 | 30.79059912 | 18.03832976 | 2.545564085 |
| homeostatic | 9dpa | 268.3893852 | 316.0852889 | 292.2373371 | 0.235839406 |
| homeostatic | 9dpa | 110.3050052 | 66.64303379 | 88.47401949 | -0.727836967 |
| homeostatic | 9dpa | 158.0604283 | 80.30924453 | 119.1848364 | -0.97618353 |
| homeostatic | 9dpa | 51.58102359 | 42.59029677 | 47.08566018 | -0.278485818 |
| homeostatic | 9dpa | 11.27495874 | 67.03246341 | 39.15371108 | 2.568266641 |
| homeostatic | 9dpa | 90.93589849 | 119.3888383 | 105.1623684 | 0.391971885 |
| homeostatic | 9dpa | 140.7327056 | 331.8509988 | 236.2918522 | 1.237666963 |
| homeostatic | 9dpa | 106.0061203 | 136.6706426 | 121.3383814 | 0.363484167 |
| homeostatic | 9dpa | 37.24702553 | 27.22565433 | 32.23633993 | -0.463357178 |
| homeostatic | 9dpa | 993.3152133 | 893.701602 | 943.5084077 | -0.152831728 |
| homeostatic | 9dpa | 201.0756122 | 225.8968498 | 213.486231 | 0.167614803 |
| homeostatic | 9dpa | 39.81939066 | 6.852843461 | 23.33611706 | -2.540748841 |
| homeostatic | 9dpa | 494.4632266 | 536.5570613 | 515.510144 | 0.114389788 |
| homeostatic | 9dpa | 277.2168076 | 230.956299 | 254.0865533 | -0.2631702 |
| homeostatic | 9dpa | 673.0948503 | 1014.349234 | 843.7220424 | 0.591631637 |
| homeostatic | 9dpa | 2010.729477 | 1863.372988 | 1937.051232 | -0.109424832 |
| homeostatic | 9dpa | 74.77134819 | 54.21705787 | 64.49420303 | -0.461103006 |
| homeostatic | 9dpa | 31.31591664 | 23.98325617 | 27.6495864 | -0.394670329 |
| homeostatic | 9dpa | 25.94679443 | 35.58385181 | 30.76532312 | 0.455806264 |
| homeostatic | 9dpa | 457.2120698 | 406.0240233 | 431.6180465 | -0.174816642 |
| homeostatic | 9dpa | 490.0721057 | 611.7830389 | 550.9275723 | 0.318592928 |

| | | | | | |
|---|---|---|---|---|---|
| homeostatic | 9dpa | 25.39061393 | 79.92287906 | 52.6567465 | 1.651422498 |
| homeostatic | 9dpa | 104.286112 | 81.96271108 | 93.12441155 | -0.344340054 |
| homeostatic | 9dpa | 357.3002494 | 265.353447 | 311.3268482 | -0.428036545 |
| homeostatic | 9dpa | 39.7822771 | 25.52966734 | 32.65597222 | -0.650630234 |
| homeostatic | 9dpa | 166.8892425 | 76.2341355 | 121.561689 | -1.131282848 |
| homeostatic | 9dpa | 26.36706182 | 33.35718113 | 29.86212147 | 0.329424209 |
| homeostatic | 9dpa | 412.4761494 | 269.3939606 | 340.935055 | -0.614500367 |
| homeostatic | 9dpa | 1524.888012 | 1391.089604 | 1457.988808 | -0.132632539 |
| homeostatic | 9dpa | 44.97580274 | 7.680463211 | 26.32813298 | -2.540815453 |
| homeostatic | 9dpa | 29.10463688 | 93.19792918 | 61.15128303 | 1.679797969 |
| homeostatic | 9dpa | 833.3487333 | 715.6647763 | 774.5067548 | -0.21808017 |
| homeostatic | 9dpa | 98.77271534 | 84.52720171 | 91.64995852 | -0.228947603 |
| homeostatic | 9dpa | 31.33309604 | 43.47951519 | 37.40630561 | 0.472369487 |
| homeostatic | 9dpa | 31.18758936 | 46.07988018 | 38.63373477 | 0.563524245 |
| homeostatic | 9dpa | 541.8092107 | 493.0288847 | 517.4190477 | -0.139692869 |
| homeostatic | 9dpa | 87.93066589 | 188.4862154 | 138.2084407 | 1.100016133 |
| homeostatic | 9dpa | 621.9307363 | 764.8939024 | 693.4123193 | 0.298349894 |
| homeostatic | 9dpa | 36.89520694 | 15.33713696 | 26.11617195 | -1.267413311 |
| homeostatic | 9dpa | 85.09656925 | 60.46623077 | 72.78140001 | -0.488643984 |
| homeostatic | 9dpa | 65.31822385 | 43.44560928 | 54.38191657 | -0.574114032 |
| homeostatic | 9dpa | 23.83516298 | 10.96939778 | 17.40228038 | -1.114006066 |
| homeostatic | 9dpa | 92.47490058 | 123.5789167 | 108.0269086 | 0.412850019 |
| homeostatic | 9dpa | 165.8730897 | 214.1682347 | 190.0206622 | 0.368128729 |
| homeostatic | 9dpa | 16.61667535 | 47.18769058 | 31.90218297 | 1.507743422 |
| homeostatic | 9dpa | 77.57329182 | 26.37003328 | 51.97166255 | -1.559373799 |
| homeostatic | 9dpa | 8453.566776 | 9259.407343 | 8856.487059 | 0.131412542 |
| homeostatic | 9dpa | 71.93131577 | 93.65544423 | 82.79338 | 0.38301752 |
| homeostatic | 9dpa | 107.6156119 | 80.76684598 | 94.19122896 | -0.413722246 |
| homeostatic | 9dpa | 30.30008472 | 40.03737957 | 35.16873214 | 0.395989531 |
| homeostatic | 9dpa | 138.8782144 | 109.8249929 | 124.3516036 | -0.333946955 |
| homeostatic | 9dpa | 417.6187947 | 539.972012 | 478.7954034 | 0.371423296 |
| homeostatic | 9dpa | 40.8858923 | 58.94715876 | 49.91652553 | 0.533012102 |
| homeostatic | 9dpa | 500.3518081 | 451.9391768 | 476.1454924 | -0.149133138 |
| homeostatic | 9dpa | 317.5097838 | 292.1268873 | 304.8183355 | -0.119848951 |
| homeostatic | 9dpa | 58.18460255 | 34.87575268 | 46.53017761 | -0.742703367 |
| homeostatic | 9dpa | 964.4060863 | 1101.197267 | 1032.801677 | 0.192927461 |
| homeostatic | 9dpa | 5890.529267 | 6724.043623 | 6307.286445 | 0.190819584 |
| homeostatic | 9dpa | 95.75689201 | 110.2955043 | 103.0261982 | 0.19879195 |
| homeostatic | 9dpa | 152.6698803 | 175.9650721 | 164.3174762 | 0.207039987 |
| homeostatic | 9dpa | 25.92621219 | 4.314753291 | 15.12048274 | -2.590096639 |
| homeostatic | 9dpa | 819.7871927 | 903.4669381 | 861.6270654 | 0.141542785 |
| homeostatic | 9dpa | 24.03283478 | 31.10055667 | 27.56669573 | 0.373171188 |
| homeostatic | 9dpa | 236.1801116 | 260.0153103 | 248.097711 | 0.133405115 |
| homeostatic | 9dpa | 611.6924812 | 689.4122634 | 650.5523723 | 0.172488118 |
| homeostatic | 9dpa | 52.05183906 | 36.10192264 | 44.07688085 | -0.525270679 |

| | | | | | |
|---|---|---|---|---|---|
| homeostatic | 9dpa | 251.2459445 | 272.0053582 | 261.6256514 | 0.122306947 |
| homeostatic | 9dpa | 66.75213093 | 205.5470578 | 136.1495944 | 1.622481221 |
| homeostatic | 9dpa | 21.18947919 | 29.82913613 | 25.50930766 | 0.484044392 |
| homeostatic | 9dpa | 54.46919839 | 35.69464451 | 45.08192145 | -0.602007834 |
| homeostatic | 9dpa | 584.7981018 | 630.6329989 | 607.7155504 | 0.110773706 |
| homeostatic | 9dpa | 355.6962986 | 327.0264692 | 341.3613839 | -0.121845835 |
| homeostatic | 9dpa | 2106.678958 | 1903.102165 | 2004.890562 | -0.145811929 |
| homeostatic | 9dpa | 121.7745538 | 84.73933502 | 103.2569444 | -0.528843064 |
| homeostatic | 9dpa | 70.59956013 | 23.75682237 | 47.17819125 | -1.571539715 |
| homeostatic | 9dpa | 102.4543915 | 33.20270471 | 67.82854812 | -1.623432812 |
| homeostatic | 9dpa | 102.4543915 | 33.20270471 | 67.82854812 | -1.623432812 |
| homeostatic | 9dpa | 217.1868376 | 261.9619073 | 239.5743725 | 0.26982499 |
| homeostatic | 9dpa | 1417.06654 | 1219.95216 | 1318.50935 | -0.216748015 |
| homeostatic | 9dpa | 69.10515771 | 79.25218907 | 74.17867339 | 0.194167585 |
| homeostatic | 9dpa | 63.98960524 | 6.845630253 | 35.41761775 | -3.218472951 |
| homeostatic | 9dpa | 403.0046785 | 428.3165059 | 415.6605922 | 0.090951515 |
| homeostatic | 9dpa | 699.3988666 | 657.9948925 | 678.6968795 | -0.092085573 |
| homeostatic | 9dpa | 167.0105975 | 98.35199863 | 132.6812981 | -0.766067601 |
| homeostatic | 9dpa | 75.26335557 | 53.25412477 | 64.25874017 | -0.505109397 |
| homeostatic | 9dpa | 32.19339384 | 18.03075244 | 25.11207314 | -0.849918574 |
| homeostatic | 9dpa | 324.531219 | 391.7712755 | 358.1512473 | 0.27509339 |
| homeostatic | 9dpa | 86.76641724 | 75.70552408 | 81.23597066 | -0.210517731 |
| homeostatic | 9dpa | 206.0741401 | 248.3256692 | 227.1999046 | 0.272262328 |
| homeostatic | 9dpa | 56.1431502 | 80.55849864 | 68.35082442 | 0.515990177 |
| homeostatic | 9dpa | 8.568968645 | 80.87093232 | 44.71995048 | 3.235791599 |
| homeostatic | 9dpa | 3318.111252 | 3484.807875 | 3401.459564 | 0.071733736 |
| homeostatic | 9dpa | 82.5596749 | 66.66300352 | 74.61133921 | -0.316018551 |
| homeostatic | 9dpa | 107.8305089 | 148.4777402 | 128.1541246 | 0.457414666 |
| homeostatic | 9dpa | 16.07996103 | 64.613549 | 40.34675501 | 2.006981986 |
| homeostatic | 9dpa | 162.0810899 | 191.6164537 | 176.8487718 | 0.239957074 |
| homeostatic | 9dpa | 1205.22939 | 1122.427399 | 1163.828394 | -0.100962523 |
| homeostatic | 9dpa | 33.90690655 | 3.506298422 | 18.70660249 | -3.261894052 |
| homeostatic | 9dpa | 119.9996323 | 40.28422533 | 80.14192879 | -1.573126565 |
| homeostatic | 9dpa | 213.4264646 | 149.5735259 | 181.4999953 | -0.512045407 |
| homeostatic | 9dpa | 37.16126076 | 19.55530584 | 28.3582833 | -0.923143511 |
| homeostatic | 9dpa | 17.80567713 | 70.14809373 | 43.97688543 | 1.979828822 |
| homeostatic | 9dpa | 236.7067009 | 109.7256373 | 173.2161691 | -1.108388461 |
| homeostatic | 9dpa | 30.61813065 | 38.50410874 | 34.5611197 | 0.32057267 |
| homeostatic | 9dpa | 421.4213257 | 386.3777311 | 403.8995284 | -0.122661076 |
| homeostatic | 9dpa | 385.7038664 | 449.206134 | 417.4550002 | 0.218664822 |
| homeostatic | 9dpa | 5.196624924 | 29.90990574 | 17.55326533 | 2.525911732 |
| homeostatic | 9dpa | 31.76311383 | 14.5002508 | 23.13168231 | -1.124181629 |
| homeostatic | 9dpa | 115.2342065 | 100.8743817 | 108.0542941 | -0.194030896 |
| homeostatic | 9dpa | 6.755612401 | 39.76774529 | 23.26167885 | 2.556574028 |
| homeostatic | 9dpa | 32.25730696 | 3.339331831 | 17.7983194 | -3.259982794 |

| | | | | | |
|---|---|---|---|---|---|
| homeostatic | 9dpa | 208.0206304 | 160.0984801 | 184.0595552 | -0.376187075 |
| homeostatic | 9dpa | 149.5059892 | 136.7288581 | 143.1174236 | -0.127756607 |
| homeostatic | 9dpa | 340.8960858 | 368.356784 | 354.6264349 | 0.111418707 |
| homeostatic | 9dpa | 59.19277327 | 38.32359854 | 48.7581859 | -0.630668454 |
| homeostatic | 9dpa | 238.9598631 | 215.5159598 | 227.2379114 | -0.140761883 |
| homeostatic | 9dpa | 80.71220901 | 71.28839817 | 76.00030359 | -0.175102575 |
| homeostatic | 9dpa | 330.6356806 | 300.2116132 | 315.4236469 | -0.138842254 |
| homeostatic | 9dpa | 167.3598364 | 57.97980657 | 112.6698215 | -1.528631342 |
| homeostatic | 9dpa | 36.30727663 | 19.18986598 | 27.7485713 | -0.931185949 |
| homeostatic | 9dpa | 29.40972281 | 18.00657765 | 23.70815023 | -0.715168789 |
| homeostatic | 9dpa | 224.7885257 | 273.6508596 | 249.2196927 | 0.281308222 |
| homeostatic | 9dpa | 513.0997629 | 556.7689451 | 534.934354 | 0.116321166 |
| homeostatic | 9dpa | 1326.302583 | 1405.658533 | 1365.980558 | 0.083341438 |
| homeostatic | 9dpa | 1245.487532 | 1527.514253 | 1386.500893 | 0.293924451 |
| homeostatic | 9dpa | 89.28000327 | 59.517154 | 74.39857863 | -0.584926971 |
| homeostatic | 9dpa | 2766.326178 | 2494.746824 | 2630.536501 | -0.148288421 |
| homeostatic | 9dpa | 12.11520263 | 49.08099176 | 30.5980972 | 2.019482937 |
| homeostatic | 9dpa | 128.2938816 | 172.0593494 | 150.1766155 | 0.42286325 |
| homeostatic | 9dpa | 46.85845535 | 95.76896866 | 71.31371201 | 1.03018751 |
| homeostatic | 9dpa | 15.19370913 | 27.99969093 | 21.59670003 | 0.882223327 |
| homeostatic | 9dpa | 51.9721912 | 43.93291157 | 47.95255138 | -0.246018292 |
| homeostatic | 9dpa | 518.2063021 | 444.7604188 | 481.4833604 | -0.220973182 |
| homeostatic | 9dpa | 136.0076519 | 109.9239573 | 122.9658046 | -0.311497561 |
| homeostatic | 9dpa | 82.44430415 | 186.6986777 | 134.571491 | 1.178216726 |
| homeostatic | 9dpa | 41.99770254 | 29.14734184 | 35.57252219 | -0.532378841 |
| homeostatic | 9dpa | 1272.951627 | 1419.653563 | 1346.302595 | 0.157634631 |
| homeostatic | 9dpa | 24.58864874 | 39.06037609 | 31.82451242 | 0.656011263 |
| homeostatic | 9dpa | 224.0697747 | 196.7531078 | 210.4114412 | -0.185217317 |
| homeostatic | 9dpa | 312.3321112 | 279.726583 | 296.0293471 | -0.15760321 |
| homeostatic | 9dpa | 77.19252356 | 60.04154635 | 68.61703495 | -0.366744102 |
| homeostatic | 9dpa | 19.75313456 | 78.62746163 | 49.19029809 | 1.99205978 |
| homeostatic | 9dpa | 65.70904588 | 52.02829658 | 58.86867123 | -0.348039026 |
| homeostatic | 9dpa | 41.85679893 | 10.60623264 | 26.23151579 | -1.977577658 |
| homeostatic | 9dpa | 10.82942287 | 44.29604229 | 27.56273258 | 2.031211945 |
| homeostatic | 9dpa | 73.42071351 | 45.99472729 | 59.7077204 | -0.682384622 |
| homeostatic | 9dpa | 2008.665047 | 2101.339061 | 2055.002054 | 0.064116972 |
| homeostatic | 9dpa | 90.63880444 | 65.76442403 | 78.20161424 | -0.458414167 |
| homeostatic | 9dpa | 68.54550497 | 52.08300341 | 60.31425419 | -0.391750057 |
| homeostatic | 9dpa | 443.6627255 | 311.7345455 | 377.6986355 | -0.510398174 |
| homeostatic | 9dpa | 90.66367906 | 15.59193563 | 53.12780734 | -2.539354435 |
| homeostatic | 9dpa | 25.60235425 | 6.520603504 | 16.06147888 | -1.96656109 |
| homeostatic | 9dpa | 23.71160072 | 33.0048134 | 28.35820706 | 0.47635403 |
| homeostatic | 9dpa | 412.5817513 | 245.5828778 | 329.0823146 | -0.748094987 |
| homeostatic | 9dpa | 180.5123985 | 236.6896222 | 208.6010104 | 0.389317498 |
| homeostatic | 9dpa | 42.32525992 | 66.93283132 | 54.62904562 | 0.656580064 |

| | | | | | |
|---|---|---|---|---|---|
| homeostatic | 9dpa | 37.11278123 | 6.51169707 | 21.81223915 | -2.500222668 |
| homeostatic | 9dpa | 813.0974141 | 849.9963925 | 831.5469033 | 0.061355396 |
| homeostatic | 9dpa | 781.0871336 | 851.2351359 | 816.1611348 | 0.125645053 |
| homeostatic | 9dpa | 63.90178293 | 11.16759675 | 37.53468984 | -2.5178388 |
| homeostatic | 9dpa | 2320.915719 | 2210.270347 | 2265.593033 | -0.070625745 |
| homeostatic | 9dpa | 66.18469613 | 32.61660226 | 49.40064919 | -1.019041214 |
| homeostatic | 9dpa | 80.41019063 | 13.95949594 | 47.18484328 | -2.527128035 |
| homeostatic | 9dpa | 44.62451752 | 72.20747533 | 58.41599643 | 0.688772084 |
| homeostatic | 9dpa | 113.2748863 | 79.86204956 | 96.56846791 | -0.497077828 |
| homeostatic | 9dpa | 49.28873795 | 39.12980852 | 44.20927324 | -0.339484239 |
| homeostatic | 9dpa | 111.6410982 | 93.13936989 | 102.390234 | -0.264910177 |
| homeostatic | 9dpa | 46.3664445 | 137.8937626 | 92.13010357 | 1.572605446 |
| homeostatic | 9dpa | 4.676962432 | 44.14859454 | 24.41277849 | 3.239120397 |
| homeostatic | 9dpa | 522.0066546 | 472.9326433 | 497.4696489 | -0.140802232 |
| homeostatic | 9dpa | 95.99634207 | 54.24072654 | 75.1185343 | -0.824029388 |
| homeostatic | 9dpa | 1262.749277 | 921.566813 | 1092.158045 | -0.454676863 |
| homeostatic | 9dpa | 78.09999458 | 64.62616775 | 71.36308116 | -0.286424147 |
| homeostatic | 9dpa | 17.43598184 | 37.82437418 | 27.63017801 | 1.115198038 |
| homeostatic | 9dpa | 86.5572958 | 138.0173206 | 112.2873082 | 0.672306575 |
| homeostatic | 9dpa | 218.7213535 | 187.8905802 | 203.3059668 | -0.224055057 |
| homeostatic | 9dpa | 15644.06106 | 17274.42116 | 16459.24111 | 0.142950708 |
| homeostatic | 9dpa | 112.7614061 | 92.07420096 | 102.4178035 | -0.298977856 |
| homeostatic | 9dpa | 103.2179628 | 84.13646801 | 93.6772154 | -0.305122375 |
| homeostatic | 9dpa | 31.67889599 | 14.12452659 | 22.90171129 | -1.170452612 |
| homeostatic | 9dpa | 42.15625912 | 87.82340802 | 64.98983357 | 1.056577663 |
| homeostatic | 9dpa | 491.5934239 | 441.9558063 | 466.7746151 | -0.153144704 |
| homeostatic | 9dpa | 9133.067086 | 10255.36056 | 9694.213825 | 0.167393801 |
| homeostatic | 9dpa | 566.9024151 | 193.6817611 | 380.2920881 | -1.550077265 |
| homeostatic | 9dpa | 58.26549744 | 73.59570166 | 65.93059955 | 0.34687207 |
| homeostatic | 9dpa | 27.00062017 | 20.08897577 | 23.54479797 | -0.451432899 |
| homeostatic | 9dpa | 467.0862732 | 502.3812759 | 484.7337745 | 0.105491684 |
| homeostatic | 9dpa | 41.62334291 | 21.89565874 | 31.75950082 | -0.920184373 |
| homeostatic | 9dpa | 114.7400059 | 76.53009105 | 95.6350485 | -0.58503429 |
| homeostatic | 9dpa | 5.824020866 | 33.1472131 | 19.48561698 | 2.512191479 |
| homeostatic | 9dpa | 110.1229545 | 36.39168571 | 73.25732013 | -1.596999926 |
| homeostatic | 9dpa | 2005.363302 | 1898.507036 | 1951.935169 | -0.079210293 |
| homeostatic | 9dpa | 55.18931876 | 47.38693986 | 51.28812931 | -0.2130554 |
| homeostatic | 9dpa | 116.6439493 | 146.4688619 | 131.5564056 | 0.321660807 |
| homeostatic | 9dpa | 282.4727619 | 258.6042999 | 270.5385309 | -0.12402569 |
| homeostatic | 9dpa | 29.02060525 | 41.99361025 | 35.50710775 | 0.527575967 |
| homeostatic | 9dpa | 61.42368925 | 6.614760569 | 34.01922491 | -3.214680544 |
| homeostatic | 9dpa | 340.2137581 | 371.5181217 | 355.8659399 | 0.129104983 |
| homeostatic | 9dpa | 263.2039125 | 233.9793867 | 248.5916496 | -0.169486387 |
| homeostatic | 9dpa | 144.2121885 | 87.664733 | 115.9384608 | -0.716573202 |
| homeostatic | 9dpa | 1348.607099 | 1116.98253 | 1232.794814 | -0.272326611 |

| | | | | | |
|---|---|---|---|---|---|
| homeostatic | 9dpa | 40.07570963 | 26.72353832 | 33.39962398 | -0.600224969 |
| homeostatic | 9dpa | 242.5125559 | 184.5218525 | 213.5172042 | -0.397839051 |
| homeostatic | 9dpa | 37.95914267 | 24.92459068 | 31.44186668 | -0.621773362 |
| homeostatic | 9dpa | 35.3511461 | 9.039582268 | 22.19536418 | -1.968166303 |
| homeostatic | 9dpa | 158.9866095 | 212.267625 | 185.6271172 | 0.418209245 |
| homeostatic | 9dpa | 89.71033861 | 108.0638735 | 98.88710608 | 0.260849865 |
| homeostatic | 9dpa | 47.53068757 | 37.91522867 | 42.72295812 | -0.322007549 |
| homeostatic | 9dpa | 440.3973942 | 383.8708659 | 412.13413 | -0.197466794 |
| homeostatic | 9dpa | 78.45930888 | 62.5628226 | 70.51106574 | -0.32661962 |
| homeostatic | 9dpa | 12.21206857 | 67.67270897 | 39.94238877 | 2.470494835 |
| homeostatic | 9dpa | 47.80587317 | 24.46503406 | 36.13545362 | -0.969256508 |
| homeostatic | 9dpa | 27.70218477 | 41.55930969 | 34.63074723 | 0.587312127 |
| homeostatic | 9dpa | 70.47547899 | 12.28455534 | 41.38001717 | -2.51975683 |
| homeostatic | 9dpa | 101.2498008 | 129.4708816 | 115.3603412 | 0.350625014 |
| homeostatic | 9dpa | 331.139179 | 293.1522043 | 312.1456917 | -0.169324254 |
| homeostatic | 9dpa | 36.01557482 | 9.390933632 | 22.70325423 | -1.941414337 |
| homeostatic | 9dpa | 33.87855168 | 64.90637084 | 49.39246126 | 0.940427381 |
| homeostatic | 9dpa | 222.6558965 | 293.2704758 | 257.9631861 | 0.397901256 |
| homeostatic | 9dpa | 295.7354773 | 323.3136907 | 309.524584 | 0.124585615 |
| homeostatic | 9dpa | 16.51975707 | 32.46724513 | 24.4935011 | 0.972265858 |
| homeostatic | 9dpa | 15.82730993 | 44.49293076 | 30.16012035 | 1.490915201 |
| homeostatic | 9dpa | 49.21443995 | 78.24817646 | 63.73130821 | 0.668907956 |
| homeostatic | 9dpa | 131.8726468 | 99.61185308 | 115.7422499 | -0.402880372 |
| homeostatic | 9dpa | 101.9042208 | 114.0305957 | 107.9674083 | 0.170378149 |
| homeostatic | 9dpa | 34.53862361 | 28.94480753 | 31.74171557 | -0.260783013 |
| homeostatic | 9dpa | 28.24385273 | 41.9621487 | 35.10300072 | 0.572803219 |
| homeostatic | 9dpa | 21.85090889 | 46.80549948 | 34.32820418 | 1.095467648 |
| homeostatic | 9dpa | 401.4088095 | 330.0024234 | 365.7056165 | -0.284683399 |
| homeostatic | 9dpa | 48.72410878 | 73.45237885 | 61.08824382 | 0.593202844 |
| homeostatic | 9dpa | 232.718068 | 194.7558099 | 213.736939 | -0.254759787 |
| homeostatic | 9dpa | 27.1258849 | 45.67911067 | 36.40249778 | 0.757401168 |
| homeostatic | 9dpa | 780.6910887 | 869.6014286 | 825.1462587 | 0.155929502 |
| homeostatic | 9dpa | 63.40431719 | 38.46319445 | 50.93375582 | -0.716841191 |
| homeostatic | 9dpa | 148.5404265 | 203.0763168 | 175.8083717 | 0.451216263 |
| homeostatic | 9dpa | 48.44954701 | 12.1567139 | 30.30313045 | -1.998662408 |
| homeostatic | 9dpa | 369.2507178 | 404.0986242 | 386.674671 | 0.135779009 |
| homeostatic | 9dpa | 1951.702637 | 2070.275222 | 2010.988929 | 0.08407091 |
| homeostatic | 9dpa | 320.0617124 | 257.1708787 | 288.6162955 | -0.318457494 |
| homeostatic | 9dpa | 98.12365033 | 82.82691562 | 90.47528298 | -0.25297813 |
| homeostatic | 9dpa | 54.18426044 | 36.63773886 | 45.41099965 | -0.559564474 |
| homeostatic | 9dpa | 34.65887993 | 22.64171869 | 28.65029931 | -0.616694412 |
| homeostatic | 9dpa | 56.83754366 | 38.41618688 | 47.62686527 | -0.572566394 |
| homeostatic | 9dpa | 2295.417279 | 2093.388523 | 2194.402901 | -0.133668487 |
| homeostatic | 9dpa | 91.72098775 | 30.76015053 | 61.24056914 | -1.577602938 |
| homeostatic | 9dpa | 2235.905953 | 2413.753876 | 2324.829914 | 0.109686128 |

| | | | | | |
|---|---|---|---|---|---|
| homeostatic | 9dpa | 610.5999099 | 549.0159052 | 579.8079075 | -0.153141257 |
| homeostatic | 9dpa | 604.5524903 | 660.1643965 | 632.3584434 | 0.126862683 |
| homeostatic | 9dpa | 62.16038911 | 39.83752202 | 50.99895557 | -0.632592692 |
| homeostatic | 9dpa | 103.720652 | 165.8184202 | 134.7695361 | 0.677287885 |
| homeostatic | 9dpa | 43.00905309 | 33.32624847 | 38.16765078 | -0.370768918 |
| homeostatic | 9dpa | 23.68581752 | 6.144667538 | 14.91524253 | -1.941901093 |
| homeostatic | 9dpa | 89.13392454 | 43.04530407 | 66.0896143 | -1.052447126 |
| homeostatic | 9dpa | 148.1686227 | 66.47593365 | 107.3222782 | -1.157404184 |
| homeostatic | 9dpa | 30.75889197 | 14.44000217 | 22.59944707 | -1.082511315 |
| homeostatic | 9dpa | 111.6600219 | 123.722127 | 117.6910745 | 0.141536022 |
| homeostatic | 9dpa | 6357.383331 | 7394.438876 | 6875.911103 | 0.218099696 |
| homeostatic | 9dpa | 19.16356477 | 31.71412671 | 25.43884574 | 0.72644353 |
| homeostatic | 9dpa | 333.8600435 | 309.0276281 | 321.4438358 | -0.103188467 |
| homeostatic | 9dpa | 84.52733354 | 108.0709764 | 96.29915495 | 0.355533322 |
| homeostatic | 9dpa | 48.25058653 | 8.375697564 | 28.31314205 | -2.528074971 |
| homeostatic | 9dpa | 132.9680842 | 22.9198656 | 77.9439749 | -2.538972185 |
| homeostatic | 9dpa | 35.05699614 | 28.24990433 | 31.65345024 | -0.303563312 |
| homeostatic | 9dpa | 56.34232756 | 44.60082447 | 50.47157601 | -0.323499701 |
| homeostatic | 9dpa | 78.76951885 | 26.32302246 | 52.54627066 | -1.583648077 |
| homeostatic | 9dpa | 119.3783926 | 139.9365048 | 129.6574487 | 0.231607953 |
| homeostatic | 9dpa | 111.6053442 | 90.90110571 | 101.253225 | -0.287880828 |
| homeostatic | 9dpa | 47.59469372 | 40.62527116 | 44.10998244 | -0.230392499 |
| homeostatic | 9dpa | 844.1513438 | 611.4887284 | 727.8200361 | -0.46589944 |
| homeostatic | 9dpa | 15.33394389 | 86.37106282 | 50.85250336 | 2.49157791 |
| homeostatic | 9dpa | 147.2572801 | 99.60349426 | 123.4303872 | -0.563539047 |
| homeostatic | 9dpa | 146.3570957 | 330.1430443 | 238.25007 | 1.172813385 |
| homeostatic | 9dpa | 52.91006643 | 32.92985942 | 42.91996292 | -0.693426369 |
| homeostatic | 9dpa | 89.4485418 | 103.7760172 | 96.61227949 | 0.218729997 |
| homeostatic | 9dpa | 313.0920549 | 283.7211709 | 298.4066129 | -0.148023641 |
| homeostatic | 9dpa | 29.96909584 | 38.60150469 | 34.28530027 | 0.366750521 |
| homeostatic | 9dpa | 34.02283516 | 72.56057265 | 53.29170391 | 1.094537885 |
| homeostatic | 9dpa | 55.487487 | 45.13523364 | 50.31136032 | -0.287870246 |
| homeostatic | 9dpa | 295.3607292 | 246.9932618 | 271.1769955 | -0.260459252 |
| homeostatic | 9dpa | 436.6405324 | 381.5708982 | 409.1057153 | -0.195584532 |
| homeostatic | 9dpa | 198.5220279 | 185.2856977 | 191.9038628 | -0.105963188 |
| homeostatic | 9dpa | 92.92474791 | 60.83591666 | 76.88033229 | -0.616151594 |
| homeostatic | 9dpa | 8.117970295 | 31.56079439 | 19.83938234 | 1.95345135 |
| homeostatic | 9dpa | 51.5637096 | 42.12810034 | 46.84590497 | -0.302175104 |
| homeostatic | 9dpa | 74.51835738 | 25.59749002 | 50.0579237 | -1.538669493 |
| homeostatic | 9dpa | 247.7352205 | 215.7080481 | 231.7216343 | -0.198271689 |
| homeostatic | 9dpa | 254.1361341 | 282.8492104 | 268.4926722 | 0.153117205 |
| homeostatic | 9dpa | 472.1202335 | 531.2841758 | 501.7022046 | 0.167373755 |
| homeostatic | 9dpa | 61.01154366 | 51.68324602 | 56.34739484 | -0.222721261 |
| homeostatic | 9dpa | 59.42617573 | 51.00174326 | 55.21395949 | -0.222747495 |
| homeostatic | 9dpa | 53.84951946 | 9.517095717 | 31.68330759 | -2.492895373 |

| | | | | | |
|---|---|---|---|---|---|
| homeostatic | 9dpa | 449.7431428 | 390.2930091 | 420.0180759 | -0.204416799 |
| homeostatic | 9dpa | 61.74567797 | 6.678663661 | 34.21217082 | -3.202379725 |
| homeostatic | 9dpa | 45.45332756 | 37.07872414 | 41.26602585 | -0.270087585 |
| homeostatic | 9dpa | 333.1553433 | 365.6267435 | 349.3910434 | 0.136131644 |
| homeostatic | 9dpa | 673.5664709 | 610.6240874 | 642.0952792 | -0.138947867 |
| homeostatic | 9dpa | 43.59364975 | 4.675064563 | 24.13435716 | -3.212325803 |
| homeostatic | 9dpa | 33.41035055 | 57.89266297 | 45.65150676 | 0.795916317 |
| homeostatic | 9dpa | 284.7628351 | 353.2480941 | 319.0054646 | 0.308938467 |
| homeostatic | 9dpa | 29.50740796 | 14.1390509 | 21.82322943 | -1.072961657 |
| homeostatic | 9dpa | 46.35601784 | 30.50351042 | 38.42976413 | -0.611877899 |
| homeostatic | 9dpa | 49.69083252 | 34.85671993 | 42.27377623 | -0.510911215 |
| homeostatic | 9dpa | 88.94585641 | 107.2453444 | 98.09560039 | 0.270452837 |
| homeostatic | 9dpa | 87.29985855 | 41.39332086 | 64.3465897 | -1.073623451 |
| homeostatic | 9dpa | 269.7797987 | 313.8001696 | 291.7899842 | 0.218736701 |
| homeostatic | 9dpa | 49.8013845 | 25.60351046 | 37.70244748 | -0.955646341 |
| homeostatic | 9dpa | 502.3626952 | 578.6687074 | 540.5157013 | 0.20615626 |
| homeostatic | 9dpa | 28.67695603 | 36.33375339 | 32.50535471 | 0.343234295 |
| homeostatic | 9dpa | 11.52276799 | 25.7418456 | 18.63230679 | 1.155453786 |
| homeostatic | 9dpa | 101.4794131 | 17.51282218 | 59.49611763 | -2.535557268 |
| homeostatic | 9dpa | 115.7803051 | 39.38889931 | 77.5846022 | -1.552922187 |
| homeostatic | 9dpa | 386.8075359 | 311.5990119 | 349.2032739 | -0.308859232 |
| homeostatic | 9dpa | 87.68831637 | 111.5356066 | 99.61196149 | 0.349759792 |
| homeostatic | 9dpa | 38.20307818 | 6.723160577 | 22.46311938 | -2.515330242 |
| homeostatic | 9dpa | 11.37070741 | 102.0150294 | 56.69286839 | 3.166490198 |
| homeostatic | 9dpa | 63.2202424 | 104.0098965 | 83.61506943 | 0.721209543 |
| homeostatic | 9dpa | 2802.729128 | 1604.158564 | 2203.443846 | -0.805130953 |
| homeostatic | 9dpa | 29.27227042 | 41.85379493 | 35.56303267 | 0.527490307 |
| homeostatic | 9dpa | 808.7577451 | 709.5977122 | 759.1777287 | -0.189346099 |
| homeostatic | 9dpa | 54.39230093 | 84.81160376 | 69.60195234 | 0.640144795 |
| homeostatic | 9dpa | 26.36573465 | 19.471647 | 22.91869083 | -0.455131596 |
| homeostatic | 9dpa | 146.0397043 | 96.62968517 | 121.3346947 | -0.596155836 |
| homeostatic | 9dpa | 13.25139356 | 73.69171606 | 43.47155481 | 2.475607101 |
| homeostatic | 9dpa | 2451.221948 | 2147.766896 | 2299.494422 | -0.190016725 |
| homeostatic | 9dpa | 36.14159488 | 23.11719689 | 29.62939589 | -0.63820982 |
| homeostatic | 9dpa | 28.40552962 | 45.03790276 | 36.72171619 | 0.657169399 |
| homeostatic | 9dpa | 122.1239311 | 191.1288134 | 156.6263723 | 0.645950389 |
| homeostatic | 9dpa | 145.327765 | 129.1806593 | 137.2542121 | -0.167746666 |
| homeostatic | 9dpa | 98.35137046 | 132.9327993 | 115.6420849 | 0.437182701 |
| homeostatic | 9dpa | 42.91446828 | 27.87573301 | 35.39510065 | -0.612320937 |
| homeostatic | 9dpa | 61.40440698 | 41.04671276 | 51.22555987 | -0.576298392 |
| homeostatic | 9dpa | 57.41313878 | 38.39433281 | 47.90373579 | -0.588905294 |
| homeostatic | 9dpa | 93.33545512 | 110.7166105 | 102.0260328 | 0.242686279 |
| homeostatic | 9dpa | 2870.278751 | 3425.099142 | 3147.688946 | 0.255228332 |
| homeostatic | 9dpa | 8.79446782 | 49.18187143 | 28.98816963 | 2.479851462 |
| homeostatic | 9dpa | 1576.911226 | 1743.234329 | 1660.072778 | 0.144431923 |

| | | | | | |
|---|---|---|---|---|---|
| homeostatic | 9dpa | 226.3578966 | 168.3510476 | 197.3544721 | -0.427803854 |
| homeostatic | 9dpa | 20.82941355 | 59.97357939 | 40.40149647 | 1.521356643 |
| homeostatic | 9dpa | 965.502005 | 820.2879551 | 892.89498 | -0.233456322 |
| homeostatic | 9dpa | 1327.952484 | 1223.623384 | 1275.787934 | -0.116666978 |
| homeostatic | 9dpa | 25.91854223 | 105.8410124 | 65.87977731 | 2.029702464 |
| homeostatic | 9dpa | 278.4223298 | 258.0957344 | 268.2590321 | -0.103658902 |
| homeostatic | 9dpa | 68.32028791 | 59.01299314 | 63.66664053 | -0.216042179 |
| homeostatic | 9dpa | 84.24774872 | 9.183162534 | 46.71545563 | -3.192864069 |
| homeostatic | 9dpa | 132.4127932 | 177.0790441 | 154.7459186 | 0.418554042 |
| homeostatic | 9dpa | 69.69955551 | 90.96541508 | 80.3324853 | 0.382150341 |
| homeostatic | 9dpa | 538.1318031 | 477.1278349 | 507.629819 | -0.170882022 |
| homeostatic | 9dpa | 242.7133351 | 266.0571161 | 254.3852256 | 0.126391218 |
| homeostatic | 9dpa | 298.7676101 | 237.3303264 | 268.0489682 | -0.333016654 |
| homeostatic | 9dpa | 298.7676101 | 237.3303264 | 268.0489682 | -0.333016654 |
| homeostatic | 9dpa | 298.7676101 | 237.3303264 | 268.0489682 | -0.333016654 |
| homeostatic | 9dpa | 317.4651221 | 401.1240197 | 359.2945709 | 0.337709355 |
| homeostatic | 9dpa | 140.8098975 | 188.4068772 | 164.6083873 | 0.417964637 |
| homeostatic | 9dpa | 22.62166314 | 39.23203263 | 30.92684788 | 0.794334635 |
| homeostatic | 9dpa | 64.07945647 | 51.44826805 | 57.76386226 | -0.330859275 |
| homeostatic | 9dpa | 56.75491208 | 76.89775932 | 66.8263357 | 0.432721369 |
| homeostatic | 9dpa | 66.77552343 | 47.63568337 | 57.2056034 | -0.486300012 |
| homeostatic | 9dpa | 33.66738083 | 23.64053594 | 28.65395838 | -0.508806109 |
| homeostatic | 9dpa | 31.60249253 | 25.28218007 | 28.4423363 | -0.303250196 |
| homeostatic | 9dpa | 189.8368224 | 159.305515 | 174.5711687 | -0.256583373 |
| homeostatic | 9dpa | 64.83375903 | 56.05506577 | 60.4444124 | -0.222931384 |
| homeostatic | 9dpa | 9100.904062 | 9685.41014 | 9393.157101 | 0.090058744 |
| homeostatic | 9dpa | 308.6584964 | 351.3940818 | 330.0262891 | 0.188591378 |
| homeostatic | 9dpa | 424.126587 | 311.3894684 | 367.7580277 | -0.445507625 |
| homeostatic | 9dpa | 41.29178214 | 70.99879968 | 56.14529091 | 0.77713869 |
| homeostatic | 9dpa | 14.88294554 | 82.99318233 | 48.93806394 | 2.477152133 |
| homeostatic | 9dpa | 29.43898631 | 23.63862701 | 26.53880666 | -0.324999291 |
| homeostatic | 9dpa | 785.624326 | 739.0680988 | 762.3462124 | -0.0866154 |
| homeostatic | 9dpa | 39.00049717 | 56.39308416 | 47.69679066 | 0.528874255 |
| homeostatic | 9dpa | 56.73811088 | 27.47667256 | 42.10739172 | -1.041436474 |
| homeostatic | 9dpa | 71.17184679 | 56.50672678 | 63.83928679 | -0.320139887 |
| homeostatic | 9dpa | 118.6745777 | 41.08148967 | 79.87803366 | -1.527702141 |
| homeostatic | 9dpa | 575.0202591 | 178.7106627 | 376.8654609 | -1.686130223 |
| homeostatic | 9dpa | 62.16162544 | 46.4531005 | 54.30736297 | -0.423554837 |
| homeostatic | 9dpa | 185.7867269 | 163.9834358 | 174.8850814 | -0.176499981 |
| homeostatic | 9dpa | 462.6639616 | 413.0702967 | 437.8671292 | -0.163067921 |
| homeostatic | 9dpa | 1291.960557 | 1383.192727 | 1337.576642 | 0.09951506 |
| homeostatic | 9dpa | 35.64812899 | 51.26228936 | 43.45520918 | 0.514059269 |
| homeostatic | 9dpa | 77.12622292 | 44.74576383 | 60.93599337 | -0.778319963 |
| homeostatic | 9dpa | 231.6257714 | 183.2481564 | 207.4369639 | -0.340426458 |
| homeostatic | 9dpa | 90.44915931 | 32.01333245 | 61.23124588 | -1.496892877 |

| | | | | | |
|---|---|---|---|---|---|
| homeostatic | 9dpa | 44.80151279 | 33.11810464 | 38.95980872 | -0.439079984 |
| homeostatic | 9dpa | 49.17524961 | 5.342930929 | 27.25909027 | -3.194257637 |
| homeostatic | 9dpa | 741.0687362 | 706.9917053 | 724.0302208 | -0.065479219 |
| homeostatic | 9dpa | 579.0322204 | 411.5931159 | 495.3126682 | -0.49299301 |
| homeostatic | 9dpa | 216.2535864 | 361.2128145 | 288.7332004 | 0.738891779 |
| homeostatic | 9dpa | 267.1252124 | 247.8663191 | 257.4957658 | -0.107685255 |
| homeostatic | 9dpa | 374.4411153 | 324.5078886 | 349.474502 | -0.210192773 |
| homeostatic | 9dpa | 1735.867974 | 1855.018093 | 1795.443033 | 0.096494182 |
| homeostatic | 9dpa | 593.2846103 | 565.5237148 | 579.4041625 | -0.064561076 |
| homeostatic | 9dpa | 361.0576248 | 498.2451454 | 429.6513851 | 0.464556684 |
| homeostatic | 9dpa | 40.03880466 | 14.1830305 | 27.11091758 | -1.492919737 |
| homeostatic | 9dpa | 495.1456488 | 549.967907 | 522.5567779 | 0.150690333 |
| homeostatic | 9dpa | 65.00168275 | 30.93885192 | 47.97026733 | -1.066027506 |
| homeostatic | 9dpa | 139.125744 | 85.10490442 | 112.1153242 | -0.707401139 |
| homeostatic | 9dpa | 378.1458815 | 327.4074188 | 352.7766501 | -0.205827443 |
| homeostatic | 9dpa | 210.5627363 | 241.7622936 | 226.162515 | 0.206081333 |
| homeostatic | 9dpa | 863.2964172 | 767.3566735 | 815.3265453 | -0.170189204 |
| homeostatic | 9dpa | 103.3614262 | 158.4291782 | 130.8953022 | 0.612892206 |
| homeostatic | 9dpa | 154.3623744 | 115.409709 | 134.8860417 | -0.423401615 |
| homeostatic | 9dpa | 682.0238621 | 737.2466187 | 709.6352404 | 0.112323043 |
| homeostatic | 9dpa | 85.10171423 | 41.62605718 | 63.36388571 | -1.035246555 |
| homeostatic | 9dpa | 52.72387423 | 65.7075402 | 59.21570722 | 0.326144351 |
| homeostatic | 9dpa | 3848.392455 | 3411.818104 | 3630.105279 | -0.173907637 |
| homeostatic | 9dpa | 21.13248511 | 35.64042033 | 28.38645272 | 0.750225392 |
| homeostatic | 9dpa | 69.80460574 | 17.78201176 | 43.79330875 | -1.970043649 |
| homeostatic | 9dpa | 69.06250903 | 17.84626041 | 43.45438472 | -1.950497062 |
| homeostatic | 9dpa | 66.87815659 | 83.19436726 | 75.03626192 | 0.315730449 |
| homeostatic | 9dpa | 11.51528324 | 31.91872116 | 21.7170022 | 1.464692464 |
| homeostatic | 9dpa | 224.325242 | 183.9088488 | 204.1170454 | -0.284893887 |
| homeostatic | 9dpa | 12.92375024 | 36.10404263 | 24.51389643 | 1.47936693 |
| homeostatic | 9dpa | 342.4672093 | 265.4526136 | 303.9599115 | -0.365441947 |
| homeostatic | 9dpa | 340.9677923 | 302.4096079 | 321.6887001 | -0.177779338 |
| homeostatic | 9dpa | 36.5109599 | 6.417562369 | 21.46426113 | -2.517622589 |
| homeostatic | 9dpa | 38.47338472 | 80.55750939 | 59.51544705 | 1.064624476 |
| homeostatic | 9dpa | 337.7397966 | 158.9259433 | 248.3328699 | -1.087649917 |
| homeostatic | 9dpa | 40.6237304 | 58.36088937 | 49.49230989 | 0.530443662 |
| homeostatic | 9dpa | 127.1928037 | 163.9214849 | 145.5571443 | 0.368924356 |
| homeostatic | 9dpa | 13.81544366 | 30.85701712 | 22.33623039 | 1.157185704 |
| homeostatic | 9dpa | 100.0477349 | 118.1088374 | 109.0782861 | 0.247706747 |
| homeostatic | 9dpa | 133.1458451 | 158.2165941 | 145.6812196 | 0.25073854 |
| homeostatic | 9dpa | 1047.644012 | 1111.285564 | 1079.464788 | 0.086022187 |
| homeostatic | 9dpa | 160.3353824 | 129.0006528 | 144.6680176 | -0.318998538 |
| homeostatic | 9dpa | 85.79340568 | 113.3483454 | 99.57087554 | 0.397891729 |
| homeostatic | 9dpa | 9.258183214 | 27.03175586 | 18.14496954 | 1.546845391 |
| homeostatic | 9dpa | 11.27495874 | 62.62123263 | 36.94809568 | 2.470255158 |

| | | | | | |
|---|---|---|---|---|---|
| homeostatic | 9dpa | 68.16055905 | 145.995545 | 107.078052 | 1.097874976 |
| homeostatic | 9dpa | 43.48074306 | 63.03790759 | 53.25932533 | 0.535854632 |
| homeostatic | 9dpa | 177.5157777 | 202.74387 | 190.1298239 | 0.194479314 |
| homeostatic | 9dpa | 33.65876938 | 24.75506459 | 29.20691698 | -0.416638014 |
| homeostatic | 9dpa | 36.63910767 | 52.37554248 | 44.50732508 | 0.514487352 |
| homeostatic | 9dpa | 5.824020866 | 33.38985073 | 19.6069358 | 2.521162778 |
| homeostatic | 9dpa | 30.55316588 | 18.31968612 | 24.436426 | -0.746425323 |
| homeostatic | 9dpa | 665.9659359 | 560.3700508 | 613.1679933 | -0.247792529 |
| homeostatic | 9dpa | 213.6889534 | 159.1661482 | 186.4275508 | -0.423619209 |
| homeostatic | 9dpa | 260.9486368 | 201.0551464 | 231.0018916 | -0.375877921 |
| homeostatic | 9dpa | 87.46504309 | 9.8510289 | 48.65803599 | -3.145957442 |
| homeostatic | 9dpa | 45.64204474 | 8.348329577 | 26.99518716 | -2.442512877 |
| homeostatic | 9dpa | 123.4781382 | 108.9159273 | 116.1970328 | -0.189948064 |
| homeostatic | 9dpa | 40.73568848 | 25.06944079 | 32.90256464 | -0.705566684 |
| homeostatic | 9dpa | 21.79088906 | 29.54749403 | 25.66919154 | 0.414953579 |
| homeostatic | 9dpa | 105.3045055 | 87.28046898 | 96.29248724 | -0.267075072 |
| homeostatic | 9dpa | 61.99079694 | 43.89169203 | 52.94124449 | -0.504957468 |
| homeostatic | 9dpa | 80.59038932 | 63.67429358 | 72.13234145 | -0.33713187 |
| homeostatic | 9dpa | 35.49523824 | 48.30111586 | 41.89817705 | 0.453971631 |
| homeostatic | 9dpa | 35.68615608 | 24.97824296 | 30.33219952 | -0.514804399 |
| homeostatic | 9dpa | 156.2057896 | 141.0834927 | 148.6446412 | -0.149922078 |
| homeostatic | 9dpa | 107.8869253 | 12.04831389 | 59.9676196 | -3.162446895 |
| homeostatic | 9dpa | 73.4902336 | 95.42978804 | 84.46001082 | 0.380415189 |
| homeostatic | 9dpa | 101.6952592 | 34.92487046 | 68.31006483 | -1.541367661 |
| homeostatic | 9dpa | 78.67538463 | 55.81561543 | 67.24550003 | -0.499505258 |
| homeostatic | 9dpa | 189.8786076 | 206.9747485 | 198.426678 | 0.131966079 |
| homeostatic | 9dpa | 46.15103477 | 24.12136496 | 35.13619986 | -0.932401695 |
| homeostatic | 9dpa | 343.4554848 | 290.1609556 | 316.8082202 | -0.241063553 |
| homeostatic | 9dpa | 182.4241247 | 150.1819494 | 166.303037 | -0.278779432 |
| homeostatic | 9dpa | 388.9479927 | 337.8408974 | 363.394445 | -0.202760546 |
| homeostatic | 9dpa | 106.3091605 | 116.7471822 | 111.5281713 | 0.146341946 |
| homeostatic | 9dpa | 162.3620941 | 185.2019019 | 173.781998 | 0.192642701 |
| homeostatic | 9dpa | 41.13537435 | 30.46862169 | 35.80199802 | -0.419734286 |
| homeostatic | 9dpa | 38.75192928 | 32.18507807 | 35.46850368 | -0.276192108 |
| homeostatic | 9dpa | 29.10891644 | 37.81743368 | 33.46317506 | 0.373108012 |
| homeostatic | 9dpa | 693.9252965 | 614.7178569 | 654.3215767 | -0.175787401 |
| homeostatic | 9dpa | 119.0299313 | 86.4917742 | 102.7608528 | -0.458840014 |
| homeostatic | 9dpa | 140.2785766 | 127.0112572 | 133.6449169 | -0.152933354 |
| homeostatic | 9dpa | 110.7093253 | 56.33461095 | 83.52196811 | -0.972572805 |
| homeostatic | 9dpa | 92.71105668 | 81.00034988 | 86.85570328 | -0.180786423 |
| homeostatic | 9dpa | 156.3887025 | 128.692525 | 142.5406137 | -0.280294801 |
| homeostatic | 9dpa | 801.4442353 | 759.7931986 | 780.6187169 | -0.07469493 |
| homeostatic | 9dpa | 85.73415814 | 110.0026583 | 97.8684082 | 0.361167077 |
| homeostatic | 9dpa | 154.034478 | 107.332529 | 130.6835035 | -0.518981635 |
| homeostatic | 9dpa | 74.85917809 | 99.89011754 | 87.37464782 | 0.424465688 |

| | | | | | |
|---|---|---|---|---|---|
| homeostatic | 9dpa | 5516.458919 | 5228.956848 | 5372.707883 | -0.076656785 |
| homeostatic | 9dpa | 24.615983 | 4.25234608 | 14.43416454 | -2.532473553 |
| homeostatic | 9dpa | 193.2380744 | 241.89273 | 217.5654022 | 0.326154155 |
| homeostatic | 9dpa | 107.3998862 | 85.76456695 | 96.58222657 | -0.317408638 |
| homeostatic | 9dpa | 43.05446191 | 7.334356993 | 25.19440945 | -2.56139963 |
| homeostatic | 9dpa | 39.41032888 | 32.22043402 | 35.81538145 | -0.288684007 |
| homeostatic | 9dpa | 61.157005 | 82.31728393 | 71.73714447 | 0.432129752 |
| homeostatic | 9dpa | 5.453979349 | 21.39142599 | 13.42270267 | 1.976896487 |
| homeostatic | 9dpa | 67.25867398 | 12.04831389 | 39.65349394 | -2.480517379 |
| homeostatic | 9dpa | 484.1546791 | 389.6561494 | 436.9054142 | -0.313183861 |
| homeostatic | 9dpa | 478.1930534 | 436.326235 | 457.2596442 | -0.132090463 |
| homeostatic | 9dpa | 1999.791365 | 1720.889235 | 1860.3403 | -0.216063484 |
| homeostatic | 9dpa | 54.64972234 | 18.63121682 | 36.64046958 | -1.560157373 |
| homeostatic | 9dpa | 58.22437767 | 46.36023322 | 52.29230544 | -0.321750082 |
| homeostatic | 9dpa | 24.79840118 | 32.69266074 | 28.74553096 | 0.407847731 |
| homeostatic | 9dpa | 136.659162 | 85.46104578 | 111.0601039 | -0.677446534 |
| homeostatic | 9dpa | 6008.377142 | 7209.961674 | 6609.169408 | 0.262965754 |
| homeostatic | 9dpa | 1685.865669 | 1764.561605 | 1725.213637 | 0.066392063 |
| homeostatic | 9dpa | 50.1756215 | 37.46324075 | 43.81943113 | -0.421228133 |
| homeostatic | 9dpa | 109.0585634 | 66.81615222 | 87.93735783 | -0.712561767 |
| homeostatic | 9dpa | 88.89385301 | 65.03610522 | 76.96497912 | -0.448753655 |
| homeostatic | 9dpa | 266.3789126 | 238.5135107 | 252.4462117 | -0.160297392 |
| homeostatic | 9dpa | 47.67126703 | 75.11487996 | 61.39307349 | 0.655554992 |
| homeostatic | 9dpa | 42.58817808 | 4.724828978 | 23.65650353 | -3.171509726 |
| homeostatic | 9dpa | 198.7613957 | 162.3605312 | 180.5609634 | -0.28448779 |
| homeostatic | 9dpa | 74.67504913 | 153.1638184 | 113.9194338 | 1.034850245 |
| homeostatic | 9dpa | 33.07661852 | 71.33099369 | 52.2038061 | 1.108401385 |
| homeostatic | 9dpa | 41.63463894 | 165.0916845 | 103.3631617 | 1.986585962 |
| homeostatic | 9dpa | 2038.650834 | 2205.380711 | 2122.015772 | 0.114192787 |
| homeostatic | 9dpa | 99.15156683 | 84.19505154 | 91.67330918 | -0.231229861 |
| homeostatic | 9dpa | 69.11045347 | 52.5623453 | 60.83639939 | -0.387335101 |
| homeostatic | 9dpa | 1090.523918 | 1318.438614 | 1204.481266 | 0.274108639 |
| homeostatic | 9dpa | 47.63199856 | 104.2493719 | 75.94068522 | 1.129275476 |
| homeostatic | 9dpa | 81.93707129 | 27.85137206 | 54.89422167 | -1.559504957 |
| homeostatic | 9dpa | 200.2006386 | 173.4283822 | 186.8145104 | -0.207417976 |
| homeostatic | 9dpa | 37.81214364 | 24.5382831 | 31.17521337 | -0.617047619 |
| homeostatic | 9dpa | 319.2348567 | 388.0715794 | 353.6532181 | 0.281449337 |
| homeostatic | 9dpa | 168.9418769 | 143.205178 | 156.0735274 | -0.243831008 |
| homeostatic | 9dpa | 40.00621291 | 10.31997713 | 25.16309502 | -1.947399579 |
| homeostatic | 9dpa | 12.84409012 | 47.72401292 | 30.28405152 | 1.892063889 |
| homeostatic | 9dpa | 826.8749367 | 1189.152087 | 1008.013512 | 0.524268649 |
| homeostatic | 9dpa | 35.05927292 | 21.69811198 | 28.37869245 | -0.682890625 |
| homeostatic | 9dpa | 412.0030075 | 517.4953163 | 464.7491619 | 0.326783909 |
| homeostatic | 9dpa | 50.12268637 | 67.0590975 | 58.59089194 | 0.42679315 |
| homeostatic | 9dpa | 34.22012836 | 21.98575406 | 28.10294121 | -0.635075296 |

| | | | | | |
|---|---|---|---|---|---|
| homeostatic | 9dpa | 64.15307085 | 16.57592231 | 40.36449658 | -1.948915899 |
| homeostatic | 9dpa | 88.76634559 | 122.6870879 | 105.7267167 | 0.468530533 |
| homeostatic | 9dpa | 50.99943608 | 30.97630509 | 40.98787059 | -0.718006156 |
| homeostatic | 9dpa | 35.67910004 | 52.54934617 | 44.11422311 | 0.565512043 |
| homeostatic | 9dpa | 48.06437567 | 30.29362611 | 39.17900089 | -0.661473871 |
| homeostatic | 9dpa | 187.6175334 | 144.8918536 | 166.2546935 | -0.372299786 |
| homeostatic | 9dpa | 306.8525187 | 338.4358192 | 322.6441689 | 0.138954729 |
| homeostatic | 9dpa | 62.11776486 | 78.2808756 | 70.19932023 | 0.341427683 |
| homeostatic | 9dpa | 77.78062195 | 50.73499297 | 64.25780746 | -0.61889578 |
| homeostatic | 9dpa | 93.72734121 | 84.24325558 | 88.9852984 | -0.162903318 |
| homeostatic | 9dpa | 54.4232768 | 43.85914057 | 49.14120868 | -0.304099503 |
| homeostatic | 9dpa | 9230.579361 | 7599.059674 | 8414.819517 | -0.280523507 |
| homeostatic | 9dpa | 113.8714326 | 73.55374772 | 93.71259017 | -0.635106417 |
| homeostatic | 9dpa | 171.4707031 | 106.3994785 | 138.9350908 | -0.688755483 |
| homeostatic | 9dpa | 74.98372015 | 63.73914514 | 69.36143265 | -0.238341349 |
| homeostatic | 9dpa | 39.07991431 | 53.35354155 | 46.21672793 | 0.444990494 |
| homeostatic | 9dpa | 155.247177 | 140.0563871 | 147.651782 | -0.151921901 |
| homeostatic | 9dpa | 207.6164929 | 173.8801541 | 190.7483235 | -0.259649338 |
| homeostatic | 9dpa | 509.7770458 | 460.4643915 | 485.1207186 | -0.144194045 |
| homeostatic | 9dpa | 1280.091607 | 1436.34357 | 1358.217589 | 0.166792343 |
| homeostatic | 9dpa | 61.91018416 | 43.80729467 | 52.85873941 | -0.495252239 |
| homeostatic | 9dpa | 27.05315043 | 37.53792526 | 32.29553785 | 0.461848473 |
| homeostatic | 9dpa | 158.8154237 | 134.6363421 | 146.7258829 | -0.236481609 |
| homeostatic | 9dpa | 64.1516635 | 72.8160616 | 68.48386255 | 0.181313927 |
| homeostatic | 9dpa | 37.4930579 | 29.65385949 | 33.57345869 | -0.343661558 |
| homeostatic | 9dpa | 63.3469508 | 51.98537886 | 57.66616483 | -0.281179954 |
| homeostatic | 9dpa | 1516.960615 | 1420.102679 | 1468.531647 | -0.093663023 |
| homeostatic | 9dpa | 27.87447765 | 33.26716559 | 30.57082162 | 0.249076803 |
| homeostatic | 9dpa | 118.5294365 | 92.20472081 | 105.3670787 | -0.368170495 |
| homeostatic | 9dpa | 30.02236366 | 38.71651829 | 34.36944097 | 0.37035838 |
| homeostatic | 9dpa | 30.02236366 | 38.71651829 | 34.36944097 | 0.37035838 |
| homeostatic | 9dpa | 30.02236366 | 38.71651829 | 34.36944097 | 0.37035838 |
| homeostatic | 9dpa | 1236.476565 | 1149.221379 | 1192.848972 | -0.104337399 |
| homeostatic | 9dpa | 86.83565327 | 118.8632601 | 102.8494567 | 0.446908637 |
| homeostatic | 9dpa | 62.48326306 | 81.41311986 | 71.94819146 | 0.381930587 |
| homeostatic | 9dpa | 33.91792936 | 8.736008836 | 21.3269691 | -1.950865577 |
| homeostatic | 9dpa | 325.4585704 | 297.4080582 | 311.4333143 | -0.133623265 |
| homeostatic | 9dpa | 657.632296 | 607.9465981 | 632.7894471 | -0.113410437 |
| homeostatic | 9dpa | 54.12372076 | 73.58930337 | 63.85651207 | 0.443997906 |
| homeostatic | 9dpa | 48.98885058 | 41.5327978 | 45.26082419 | -0.245363716 |
| homeostatic | 9dpa | 2303.212828 | 2176.175045 | 2239.693936 | -0.081576658 |
| homeostatic | 9dpa | 69.10031747 | 169.6247013 | 119.3625094 | 1.295351983 |
| homeostatic | 9dpa | 704.9438267 | 650.7880243 | 677.8659255 | -0.115197785 |
| homeostatic | 9dpa | 168.6902212 | 426.9801662 | 297.8351937 | 1.339765553 |
| homeostatic | 9dpa | 108.0463243 | 81.29111924 | 94.66872175 | -0.407744972 |

| | | | | | |
|---|---|---|---|---|---|
| homeostatic | 9dpa | 457.2542713 | 361.1665976 | 409.2104344 | -0.34117732 |
| homeostatic | 9dpa | 558.5138897 | 509.2674498 | 533.8906697 | -0.133804605 |
| homeostatic | 9dpa | 461.8100473 | 425.987536 | 443.8987916 | -0.114846855 |
| homeostatic | 9dpa | 36.24626514 | 147.0380919 | 91.64217853 | 2.020659818 |
| homeostatic | 9dpa | 75.91554653 | 28.10800298 | 52.01177475 | -1.433719707 |
| homeostatic | 9dpa | 75.91554653 | 28.10800298 | 52.01177475 | -1.433719707 |
| homeostatic | 9dpa | 230.5727684 | 263.4808076 | 247.026788 | 0.195220242 |
| homeostatic | 9dpa | 154.9911682 | 52.65597465 | 103.8235714 | -1.559017954 |
| homeostatic | 9dpa | 34.81112044 | 18.91962584 | 26.86537314 | -0.882231065 |
| homeostatic | 9dpa | 148.6414315 | 161.2912383 | 154.9663349 | 0.127180096 |
| homeostatic | 9dpa | 42.07511361 | 26.00511371 | 34.04011366 | -0.69141902 |
| homeostatic | 9dpa | 55.26094713 | 45.97046169 | 50.61570441 | -0.248563045 |
| homeostatic | 9dpa | 111.7679353 | 38.19893234 | 74.98343384 | -1.550049858 |
| homeostatic | 9dpa | 63.99421502 | 76.34329593 | 70.16875547 | 0.244851385 |
| homeostatic | 9dpa | 505.7297967 | 461.2458735 | 483.4878351 | -0.129020024 |
| homeostatic | 9dpa | 4.417131185 | 24.80789109 | 14.61251114 | 2.489234463 |
| homeostatic | 9dpa | 29.21303694 | 36.00602187 | 32.6095294 | 0.29429984 |
| homeostatic | 9dpa | 17.26921254 | 27.98139672 | 22.62530463 | 0.699883993 |
| homeostatic | 9dpa | 912.1999895 | 686.0580985 | 799.129044 | -0.411902884 |
| homeostatic | 9dpa | 381.7429804 | 306.1711285 | 343.9570545 | -0.317337531 |
| homeostatic | 9dpa | 201.9877751 | 143.079697 | 172.5337361 | -0.498499082 |
| homeostatic | 9dpa | 35.13576263 | 28.72914085 | 31.93245174 | -0.313140546 |
| homeostatic | 9dpa | 201.1605904 | 235.4818391 | 218.3212147 | 0.229954952 |
| homeostatic | 9dpa | 1376.586892 | 1103.299966 | 1239.943429 | -0.32011801 |
| homeostatic | 9dpa | 1576.292419 | 2635.537148 | 2105.914784 | 0.741655056 |
| homeostatic | 9dpa | 102.8309153 | 18.03029428 | 60.43060479 | -2.515178771 |
| homeostatic | 9dpa | 523.786798 | 556.2632569 | 540.0250274 | 0.088180944 |
| homeostatic | 9dpa | 151.9575219 | 117.8667046 | 134.9121133 | -0.364683341 |
| homeostatic | 9dpa | 191.8521093 | 164.4011356 | 178.1266225 | -0.227491744 |
| homeostatic | 9dpa | 55.53889297 | 70.36504868 | 62.95197083 | 0.338622231 |
| homeostatic | 9dpa | 30.88522606 | 5.509897521 | 18.19756179 | -2.474530241 |
| homeostatic | 9dpa | 7.666971945 | 42.04931408 | 24.85814301 | 2.450649305 |
| homeostatic | 9dpa | 83.71056688 | 60.52709232 | 72.1188296 | -0.462437705 |
| homeostatic | 9dpa | 6.221124584 | 35.79902308 | 21.01007383 | 2.523947952 |
| homeostatic | 9dpa | 145.2972413 | 161.9863926 | 153.6418169 | 0.157356171 |
| homeostatic | 9dpa | 143.9623261 | 317.7599295 | 230.8611278 | 1.14276717 |
| homeostatic | 9dpa | 545.0961951 | 444.0543987 | 494.5752969 | -0.296500173 |
| homeostatic | 9dpa | 62.82642046 | 97.85796959 | 80.34219502 | 0.643358272 |
| homeostatic | 9dpa | 125.2875289 | 42.13618376 | 83.71185633 | -1.571349046 |
| homeostatic | 9dpa | 26.76613989 | 81.87136887 | 54.31875438 | 1.614663722 |
| homeostatic | 9dpa | 67.80916052 | 39.26628961 | 53.53772506 | -0.795548511 |
| homeostatic | 9dpa | 69.03427921 | 43.29701587 | 56.16564754 | -0.672747344 |
| homeostatic | 9dpa | 571.9714172 | 659.0471215 | 615.5092694 | 0.203904339 |
| homeostatic | 9dpa | 16.3791185 | 35.63939861 | 26.00925855 | 1.124287899 |
| homeostatic | 9dpa | 31.31827313 | 63.35493873 | 47.33660593 | 1.013926587 |

| | | | | | |
|---|---|---|---|---|---|
| homeostatic | 9dpa | 98.69451439 | 64.11987683 | 81.40719561 | -0.617120774 |
| homeostatic | 9dpa | 26.08768226 | 9.472703068 | 17.78019266 | -1.44557025 |
| homeostatic | 9dpa | 659.835321 | 598.7917112 | 629.3135161 | -0.142151067 |
| homeostatic | 9dpa | 2966.7071 | 3161.556555 | 3064.131828 | 0.091088685 |
| homeostatic | 9dpa | 34.85642181 | 20.79685661 | 27.82663921 | -0.732419313 |
| homeostatic | 9dpa | 476.3788705 | 500.5157937 | 488.4473321 | 0.077733783 |
| homeostatic | 9dpa | 62.96333293 | 85.60137356 | 74.28235325 | 0.442909427 |
| homeostatic | 9dpa | 72.41809505 | 90.91797405 | 81.66803455 | 0.337241051 |
| homeostatic | 9dpa | 114.2597971 | 52.98989837 | 83.62484772 | -1.108733851 |
| homeostatic | 9dpa | 204.2486734 | 92.86071416 | 148.5546938 | -1.136794711 |
| homeostatic | 9dpa | 86.97673674 | 106.5702842 | 96.77351046 | 0.291650742 |
| homeostatic | 9dpa | 26.68383116 | 12.85536212 | 19.76959664 | -1.051775207 |
| homeostatic | 9dpa | 50.88751522 | 38.79809604 | 44.84280563 | -0.377505635 |
| homeostatic | 9dpa | 53.17861068 | 9.8510289 | 31.51481979 | -2.425381312 |
| homeostatic | 9dpa | 45.63698648 | 35.02542953 | 40.331208 | -0.383718668 |
| homeostatic | 9dpa | 114.1397317 | 95.32283243 | 104.7312821 | -0.260296637 |
| homeostatic | 9dpa | 73.06987979 | 59.21286881 | 66.1413743 | -0.305569654 |
| homeostatic | 9dpa | 69.29098838 | 79.37222022 | 74.3316043 | 0.191015474 |
| homeostatic | 9dpa | 6827.59668 | 6320.304931 | 6573.950806 | -0.111485624 |
| homeostatic | 9dpa | 50.92867655 | 70.05614451 | 60.49241053 | 0.460665089 |
| homeostatic | 9dpa | 206.7992514 | 380.4830472 | 293.6411493 | 0.879624179 |
| homeostatic | 9dpa | 1988.42449 | 2413.364363 | 2200.894426 | 0.279355538 |
| homeostatic | 9dpa | 22.46499094 | 31.03297898 | 26.74898496 | 0.476717032 |
| homeostatic | 9dpa | 305.3125178 | 336.2323662 | 320.772442 | 0.138747217 |
| homeostatic | 9dpa | 47.49030577 | 12.35552777 | 29.92291677 | -1.933316332 |
| homeostatic | 9dpa | 483.0081581 | 543.1963561 | 513.1022571 | 0.171169496 |
| homeostatic | 9dpa | 75.44898106 | 32.64461303 | 54.04679705 | -1.213469563 |
| homeostatic | 9dpa | 2441.319545 | 2674.203102 | 2557.761323 | 0.131563654 |
| homeostatic | 9dpa | 61.97693694 | 30.02984452 | 46.00339073 | -1.038094412 |
| homeostatic | 9dpa | 12.51961673 | 46.63986937 | 29.57974305 | 1.899470755 |
| homeostatic | 9dpa | 1143.66986 | 1003.872547 | 1073.771204 | -0.187702786 |
| homeostatic | 9dpa | 30.30452841 | 48.55851443 | 39.43152142 | 0.686167666 |
| homeostatic | 9dpa | 36.65137934 | 42.64935265 | 39.65036599 | 0.226035003 |
| homeostatic | 9dpa | 51.19206058 | 41.56677372 | 46.37941715 | -0.297064866 |
| homeostatic | 9dpa | 194.0401978 | 224.7120817 | 209.3761398 | 0.216062172 |
| homeostatic | 9dpa | 1084.138657 | 1210.339203 | 1147.23893 | 0.160141626 |
| homeostatic | 9dpa | 475.0373346 | 324.2474524 | 399.6423935 | -0.550865612 |
| homeostatic | 9dpa | 217.7043886 | 176.5082319 | 197.1063103 | -0.300308741 |
| homeostatic | 9dpa | 44.16032786 | 66.91282223 | 55.53657505 | 0.598488528 |
| homeostatic | 9dpa | 20.12404644 | 53.00190077 | 36.5629736 | 1.39543004 |
| homeostatic | 9dpa | 100.6013442 | 86.54788744 | 93.57461583 | -0.217635909 |
| homeostatic | 9dpa | 150.394205 | 195.4278281 | 172.9110166 | 0.375590431 |
| homeostatic | 9dpa | 15.85315136 | 40.57928237 | 28.21621686 | 1.353822154 |
| homeostatic | 9dpa | 418.5032752 | 363.9128823 | 391.2080788 | -0.197490016 |
| homeostatic | 9dpa | 33.46292326 | 23.39658917 | 28.42975621 | -0.530132984 |

| | | | | | |
|---|---|---|---|---|---|
| homeostatic | 9dpa | 156.5068189 | 130.7679082 | 143.6373636 | -0.253270525 |
| homeostatic | 9dpa | 68.44249716 | 98.71735292 | 83.57992504 | 0.526722482 |
| homeostatic | 9dpa | 69.74458155 | 8.014396394 | 38.87948897 | -3.115979367 |
| homeostatic | 9dpa | 943.0807767 | 889.4131302 | 916.2469535 | -0.082604852 |
| homeostatic | 9dpa | 48.16014823 | 23.76309799 | 35.96162311 | -1.01102366 |
| homeostatic | 9dpa | 516.2755911 | 307.731182 | 412.0033865 | -0.747548494 |
| homeostatic | 9dpa | 36.99138589 | 47.71292666 | 42.35215628 | 0.380424975 |
| homeostatic | 9dpa | 2368.014313 | 2524.288109 | 2446.151211 | 0.093651281 |
| homeostatic | 9dpa | 196.2687003 | 164.8228641 | 180.5457822 | -0.248958168 |
| homeostatic | 9dpa | 565.5805589 | 518.0986682 | 541.8396135 | -0.129198115 |
| homeostatic | 9dpa | 65.78875696 | 29.30825798 | 47.54850747 | -1.167669061 |
| homeostatic | 9dpa | 2383.122598 | 2639.417859 | 2511.270228 | 0.148019187 |
| homeostatic | 9dpa | 1774.508301 | 1337.193466 | 1555.850884 | -0.408586526 |
| homeostatic | 9dpa | 1774.508301 | 1337.193466 | 1555.850884 | -0.408586526 |
| homeostatic | 9dpa | 97.17655744 | 48.01047723 | 72.59351733 | -1.01678222 |
| homeostatic | 9dpa | 35.8230075 | 101.0758251 | 68.44941628 | 1.495490472 |
| homeostatic | 9dpa | 8.874698462 | 48.18343851 | 28.52906848 | 2.442534692 |
| homeostatic | 9dpa | 28.17459133 | 35.23012894 | 31.70236014 | 0.302334078 |
| homeostatic | 9dpa | 76.28040916 | 46.35179644 | 61.3161028 | -0.718845123 |
| homeostatic | 9dpa | 35.2492269 | 29.98183459 | 32.61553075 | -0.240534419 |
| homeostatic | 9dpa | 140.3685717 | 121.724885 | 131.0467284 | -0.211353771 |
| homeostatic | 9dpa | 90.74810318 | 30.51770246 | 60.63290282 | -1.57040426 |
| homeostatic | 9dpa | 32.71095287 | 39.65459155 | 36.18277221 | 0.282617773 |
| homeostatic | 9dpa | 236.2357427 | 163.0446697 | 199.6402062 | -0.535707795 |
| homeostatic | 9dpa | 128.5545019 | 149.6805626 | 139.1175323 | 0.209111391 |
| homeostatic | 9dpa | 1847.09631 | 2040.836275 | 1943.966292 | 0.144935577 |
| homeostatic | 9dpa | 105.7384879 | 147.6682485 | 126.7033682 | 0.481492667 |
| homeostatic | 9dpa | 178.3669675 | 162.4809713 | 170.4239694 | -0.131766614 |
| homeostatic | 9dpa | 1092.230925 | 957.2570672 | 1024.743996 | -0.189004382 |
| homeostatic | 9dpa | 1011.87077 | 1082.272704 | 1047.071737 | 0.096958164 |
| homeostatic | 9dpa | 31.78368429 | 86.02730477 | 58.90549453 | 1.434751951 |
| homeostatic | 9dpa | 92.85623896 | 60.65354948 | 76.75489422 | -0.614474347 |
| homeostatic | 9dpa | 61.54588112 | 89.93520966 | 75.74054539 | 0.550704559 |
| homeostatic | 9dpa | 174.4865315 | 156.0637886 | 165.2751601 | -0.164026329 |
| homeostatic | 9dpa | 110.7279195 | 127.3055175 | 119.0167185 | 0.209656786 |
| homeostatic | 9dpa | 755.8859822 | 858.6484811 | 807.2672316 | 0.183626418 |
| homeostatic | 9dpa | 1358.857471 | 1421.236164 | 1390.046817 | 0.065951392 |
| homeostatic | 9dpa | 1370.88023 | 1453.39246 | 1412.136345 | 0.084161949 |
| homeostatic | 9dpa | 24.30058284 | 35.83551919 | 30.06805102 | 0.560414229 |
| homeostatic | 9dpa | 31822.57356 | 33795.05986 | 32808.81671 | 0.086766615 |
| homeostatic | 9dpa | 93.9002722 | 57.16727204 | 75.53377212 | -0.715771218 |
| homeostatic | 9dpa | 77.0515752 | 436.1626822 | 256.6071287 | 2.501003824 |
| homeostatic | 9dpa | 53.69400893 | 70.16722962 | 61.93061927 | 0.387780849 |
| homeostatic | 9dpa | 328.9635806 | 350.8448819 | 339.9042312 | 0.095874414 |
| homeostatic | 9dpa | 34.72161562 | 12.44615017 | 23.58388289 | -1.47083783 |

| | | | | | |
|---|---|---|---|---|---|
| homeostatic | 9dpa | 138.041334 | 313.258536 | 225.649935 | 1.182162694 |
| homeostatic | 9dpa | 121.2433634 | 99.79236699 | 110.5178652 | -0.288328291 |
| homeostatic | 9dpa | 52.80039696 | 42.43314871 | 47.61677284 | -0.309235153 |
| homeostatic | 9dpa | 71.95912648 | 90.10277776 | 81.03095212 | 0.315630008 |
| homeostatic | 9dpa | 26.05183393 | 36.45971262 | 31.25577327 | 0.487181576 |
| homeostatic | 9dpa | 29.88059331 | 114.1969153 | 72.03875431 | 1.933997521 |
| homeostatic | 9dpa | 29.55617097 | 38.36423388 | 33.96020242 | 0.372180992 |
| homeostatic | 9dpa | 942.9822737 | 1032.255519 | 987.6188965 | 0.132883554 |
| homeostatic | 9dpa | 69.79488312 | 61.56931657 | 65.68209984 | -0.189384623 |
| homeostatic | 9dpa | 312.5629081 | 359.1841737 | 335.8735409 | 0.198209667 |
| homeostatic | 9dpa | 195.2443602 | 211.0332141 | 203.1387871 | 0.115097532 |
| homeostatic | 9dpa | 211.0398228 | 164.1908837 | 187.6153532 | -0.366609438 |
| homeostatic | 9dpa | 25.57208815 | 54.47340773 | 40.02274794 | 1.090119414 |
| homeostatic | 9dpa | 78.10780589 | 88.53701201 | 83.32240895 | 0.173035602 |
| homeostatic | 9dpa | 74.82839373 | 86.0173885 | 80.42289111 | 0.198533552 |
| homeostatic | 9dpa | 114.8307956 | 75.80580925 | 95.31830244 | -0.595795481 |
| homeostatic | 9dpa | 1781.390792 | 2012.415289 | 1896.903041 | 0.175253066 |
| homeostatic | 9dpa | 618.7808602 | 671.2616824 | 645.0212713 | 0.12024927 |
| homeostatic | 9dpa | 1160.229238 | 1308.663765 | 1234.446501 | 0.174693448 |
| homeostatic | 9dpa | 56.2445465 | 10.51889527 | 33.38172088 | -2.411880244 |
| homeostatic | 9dpa | 172.275026 | 86.25148461 | 129.2632553 | -0.996612942 |
| homeostatic | 9dpa | 86.5116524 | 54.77378298 | 70.64271769 | -0.658150414 |
| homeostatic | 9dpa | 63.98330159 | 88.53939611 | 76.26134885 | 0.466074515 |
| homeostatic | 9dpa | 40.27329589 | 58.1698859 | 49.2215909 | 0.528226244 |
| homeostatic | 9dpa | 477.0694602 | 511.1651532 | 494.1173067 | 0.099436498 |
| homeostatic | 9dpa | 113.5247708 | 165.7786282 | 139.6516995 | 0.543411393 |
| homeostatic | 9dpa | 847.296583 | 783.584802 | 815.4406925 | -0.113828681 |
| homeostatic | 9dpa | 36.12038125 | 21.91135668 | 29.01586897 | -0.717126386 |
| homeostatic | 9dpa | 46.53849771 | 55.62931561 | 51.08390666 | 0.274752944 |
| homeostatic | 9dpa | 39.35039652 | 6.860706524 | 23.10555152 | -2.520387574 |
| homeostatic | 9dpa | 30.64451111 | 23.15692054 | 26.90071583 | -0.401509923 |
| homeostatic | 9dpa | 40.06902219 | 10.23861114 | 25.15381666 | -1.975708257 |
| homeostatic | 9dpa | 37.88539136 | 29.50763358 | 33.69651247 | -0.371246028 |
| homeostatic | 9dpa | 37.61076692 | 4.314753291 | 20.96276011 | -3.12575173 |
| homeostatic | 9dpa | 23.41003667 | 6.227528302 | 14.81878248 | -1.905595771 |
| homeostatic | 9dpa | 27.56213717 | 33.62950517 | 30.59582117 | 0.294789935 |
| homeostatic | 9dpa | 46.51617098 | 56.12914995 | 51.32266046 | 0.256193404 |
| homeostatic | 9dpa | 335.1270152 | 297.7319098 | 316.4294625 | -0.169419843 |
| homeostatic | 9dpa | 368.9131472 | 320.9279737 | 344.9205604 | -0.198153602 |
| homeostatic | 9dpa | 387.548498 | 425.9115679 | 406.730033 | 0.133853835 |
| homeostatic | 9dpa | 15.00067624 | 58.30023137 | 36.65045381 | 1.960115813 |
| homeostatic | 9dpa | 103.3706701 | 160.1008268 | 131.7357484 | 0.633014577 |
| homeostatic | 9dpa | 32.28919548 | 14.94861309 | 23.61890429 | -1.119172884 |
| homeostatic | 9dpa | 27.69887737 | 7.400276104 | 17.54957674 | -1.899480351 |
| homeostatic | 9dpa | 35.52804881 | 66.04911959 | 50.7885842 | 0.891546311 |

| | | | | | |
|---|---|---|---|---|---|
| homeostatic | 9dpa | 47.58985435 | 8.68226276 | 28.13605855 | -2.447124073 |
| homeostatic | 9dpa | 34.50629761 | 21.17539168 | 27.84084465 | -0.715844266 |
| homeostatic | 9dpa | 786.3359493 | 745.1790742 | 765.7575117 | -0.07904515 |
| homeostatic | 9dpa | 41.18131978 | 29.65371916 | 35.41751947 | -0.463319882 |
| homeostatic | 9dpa | 68.54754013 | 106.9789303 | 87.76323523 | 0.640902017 |
| homeostatic | 9dpa | 97.68284515 | 115.8037938 | 106.7433195 | 0.245589139 |
| homeostatic | 9dpa | 135.9205648 | 152.9692445 | 144.4449047 | 0.173598743 |
| homeostatic | 9dpa | 6000.522394 | 6700.699941 | 6350.611167 | 0.15925206 |
| homeostatic | 9dpa | 19.60045192 | 33.33498898 | 26.46772045 | 0.766530977 |
| homeostatic | 9dpa | 1820.678514 | 2061.967257 | 1941.322886 | 0.179301707 |
| homeostatic | 9dpa | 41.68413227 | 35.8835529 | 38.78384258 | -0.228826002 |
| homeostatic | 9dpa | 50.79292123 | 67.5189892 | 59.15595521 | 0.415286135 |
| homeostatic | 9dpa | 663.0203828 | 564.0612712 | 613.540827 | -0.233178061 |
| homeostatic | 9dpa | 31.34250521 | 13.70937098 | 22.5259381 | -1.189966542 |
| homeostatic | 9dpa | 774.0219762 | 512.8601074 | 643.4410418 | -0.593025401 |
| homeostatic | 9dpa | 45.29590203 | 55.93713593 | 50.61651898 | 0.314125458 |
| homeostatic | 9dpa | 5153.744995 | 6039.024609 | 5596.384802 | 0.228756609 |
| homeostatic | 9dpa | 64.22636007 | 43.78904922 | 54.00770465 | -0.542597622 |
| homeostatic | 9dpa | 5.564274103 | 30.26358861 | 17.91393135 | 2.446717381 |
| homeostatic | 9dpa | 68.28900325 | 12.85642755 | 40.5727154 | -2.403858439 |
| homeostatic | 9dpa | 137.4615905 | 176.1764788 | 156.8190346 | 0.353958301 |
| homeostatic | 9dpa | 887.1211798 | 966.0461762 | 926.583678 | 0.121620707 |
| homeostatic | 9dpa | 35.05688646 | 9.289760703 | 22.17332358 | -1.909016328 |
| homeostatic | 9dpa | 38.66778433 | 20.44971309 | 29.55874871 | -0.915607785 |
| homeostatic | 9dpa | 129.8382718 | 97.97299138 | 113.9056316 | -0.406331221 |
| homeostatic | 9dpa | 111.5805537 | 87.65886442 | 99.61970907 | -0.34451899 |
| homeostatic | 9dpa | 291.0419735 | 217.6352475 | 254.3386105 | -0.417097225 |
| homeostatic | 9dpa | 168.3515199 | 183.2630344 | 175.8072771 | 0.127964956 |
| homeostatic | 9dpa | 1242.579796 | 1670.073273 | 1456.326535 | 0.426714543 |
| homeostatic | 9dpa | 65.96205504 | 57.25620556 | 61.6091303 | -0.19994258 |
| homeostatic | 9dpa | 206.2809968 | 292.3523171 | 249.3166569 | 0.503745104 |
| homeostatic | 9dpa | 3260.281909 | 3605.427602 | 3432.854756 | 0.145139683 |
| homeostatic | 9dpa | 37.36715911 | 18.91196053 | 28.13955982 | -0.980764906 |
| homeostatic | 9dpa | 29.76348113 | 54.78895314 | 42.27621714 | 0.882248848 |
| homeostatic | 9dpa | 257.5483425 | 214.839322 | 236.1938322 | -0.26533616 |
| homeostatic | 9dpa | 43.06754766 | 11.27116072 | 27.16935419 | -1.934796653 |
| homeostatic | 9dpa | 237.8358504 | 104.7820979 | 171.3089741 | -1.181897776 |
| homeostatic | 9dpa | 67.06159073 | 83.72341655 | 75.39250364 | 0.313344678 |
| homeostatic | 9dpa | 69.44281187 | 208.2650949 | 138.8539534 | 1.584094742 |
| homeostatic | 9dpa | 92.95435467 | 144.6451529 | 118.7997538 | 0.641218502 |
| homeostatic | 9dpa | 1007.021824 | 1091.159764 | 1049.090794 | 0.113999485 |
| homeostatic | 9dpa | 61.41073223 | 40.21845773 | 50.81459498 | -0.60461595 |
| homeostatic | 9dpa | 204.9485008 | 186.0490637 | 195.4987822 | -0.141677874 |
| homeostatic | 9dpa | 56.12362332 | 43.64824785 | 49.88593559 | -0.36213671 |
| homeostatic | 9dpa | 148.5637541 | 108.2631723 | 128.4134632 | -0.461946152 |

| | | | | | |
|---|---|---|---|---|---|
| homeostatic | 9dpa | 369.3312707 | 393.632918 | 381.4820944 | 0.093825611 |
| homeostatic | 9dpa | 12.48004471 | 66.86717273 | 39.67360872 | 2.422938948 |
| homeostatic | 9dpa | 54.86260315 | 38.38303863 | 46.62282089 | -0.522130075 |
| homeostatic | 9dpa | 72.04182776 | 13.14072295 | 42.59127535 | -2.459182928 |
| homeostatic | 9dpa | 38.04247171 | 22.95320143 | 30.49783657 | -0.736578987 |
| homeostatic | 9dpa | 3418.733844 | 3049.400135 | 3234.066989 | -0.164678636 |
| homeostatic | 9dpa | 114.0257925 | 149.3771813 | 131.7014869 | 0.388647783 |
| homeostatic | 9dpa | 62.43618899 | 50.65217451 | 56.54418175 | -0.307637753 |
| homeostatic | 9dpa | 11.58539624 | 43.50374936 | 27.5445728 | 1.907562805 |
| homeostatic | 9dpa | 24.42725398 | 33.76605146 | 29.09665272 | 0.471915746 |
| homeostatic | 9dpa | 67.83537855 | 17.95435012 | 42.89486433 | -1.917215541 |
| homeostatic | 9dpa | 24.00614925 | 36.83790212 | 30.42202568 | 0.614643392 |
| homeostatic | 9dpa | 42.02199244 | 53.32333513 | 47.67266379 | 0.32943558 |
| homeostatic | 9dpa | 80.86609842 | 104.0162832 | 92.4411908 | 0.368174067 |
| homeostatic | 9dpa | 39.38151316 | 14.72719867 | 27.05435592 | -1.42446147 |
| homeostatic | 9dpa | 272.4466594 | 294.0877111 | 283.2671852 | 0.115002074 |
| homeostatic | 9dpa | 25.11610153 | 6.819252164 | 15.96767685 | -1.877009321 |
| homeostatic | 9dpa | 199.4421746 | 167.4262374 | 183.434206 | -0.248613555 |
| homeostatic | 9dpa | 296.3004196 | 146.3059882 | 221.3032039 | -1.017352843 |
| homeostatic | 9dpa | 27.84302863 | 36.74568935 | 32.29435899 | 0.380410126 |
| homeostatic | 9dpa | 23.79289743 | 10.65854678 | 17.22572211 | -1.159238982 |
| homeostatic | 9dpa | 102.1568558 | 148.9103732 | 125.5336145 | 0.543931868 |
| homeostatic | 9dpa | 40.52489607 | 29.51878349 | 35.02183978 | -0.456826707 |
| homeostatic | 9dpa | 59.1211495 | 121.3322671 | 90.22670828 | 1.037330128 |
| homeostatic | 9dpa | 720.9067835 | 610.7350937 | 665.8209386 | -0.237772038 |
| homeostatic | 9dpa | 147.8319018 | 108.268434 | 128.0501679 | -0.449853062 |
| homeostatic | 9dpa | 138.2729264 | 82.52308803 | 110.3980072 | -0.745784083 |
| homeostatic | 9dpa | 1076.466745 | 1219.407691 | 1147.937218 | 0.180133285 |
| homeostatic | 9dpa | 74.34143589 | 110.3040455 | 92.32274072 | 0.566261439 |
| homeostatic | 9dpa | 4.676962432 | 25.8900165 | 15.28348946 | 2.468989749 |
| homeostatic | 9dpa | 142.451287 | 92.180764 | 117.3160255 | -0.628426793 |
| homeostatic | 9dpa | 617.6842864 | 531.0945309 | 574.3894087 | -0.217979146 |
| homeostatic | 9dpa | 143.1493145 | 99.49619393 | 121.3227542 | -0.527182764 |
| homeostatic | 9dpa | 12.73173106 | 47.74299336 | 30.23736221 | 1.906625967 |
| homeostatic | 9dpa | 37.16528057 | 25.22059329 | 31.19293693 | -0.578575 |
| homeostatic | 9dpa | 190.9344713 | 157.9138316 | 174.4241515 | -0.278465298 |
| homeostatic | 9dpa | 45.37313124 | 30.39420565 | 37.88366845 | -0.575730393 |
| homeostatic | 9dpa | 23.58653929 | 4.174164788 | 13.88035204 | -2.48259943 |
| homeostatic | 9dpa | 1032.050431 | 978.8510918 | 1005.450761 | -0.077580043 |
| homeostatic | 9dpa | 40.24695264 | 34.43279609 | 37.33987437 | -0.231315549 |
| homeostatic | 9dpa | 939.7881976 | 864.2610239 | 902.0246107 | -0.121202321 |
| homeostatic | 9dpa | 387.1703646 | 363.2937209 | 375.2320427 | -0.094921384 |
| homeostatic | 9dpa | 74.13398707 | 45.54160221 | 59.83779464 | -0.703708785 |
| homeostatic | 9dpa | 31.53633347 | 122.635094 | 77.08571373 | 1.958069989 |
| homeostatic | 9dpa | 64.00193772 | 24.08629377 | 44.04411574 | -1.40612125 |

| | | | | | |
|---|---|---|---|---|---|
| homeostatic | 9dpa | 123.5347287 | 166.9948595 | 145.2647941 | 0.431384315 |
| homeostatic | 9dpa | 34.13553232 | 43.2420701 | 38.68880121 | 0.345590543 |
| homeostatic | 9dpa | 409.224129 | 448.9825745 | 429.1033517 | 0.130688222 |
| homeostatic | 9dpa | 125.7203805 | 87.18697777 | 106.4536791 | -0.529639471 |
| homeostatic | 9dpa | 131.9044693 | 162.9344111 | 147.4194402 | 0.305447629 |
| homeostatic | 9dpa | 26.64236952 | 17.80081139 | 22.22159046 | -0.58707356 |
| homeostatic | 9dpa | 65.01319397 | 45.51772124 | 55.26545761 | -0.526594564 |
| homeostatic | 9dpa | 16.17210205 | 36.91189094 | 26.54199649 | 1.186867909 |
| homeostatic | 9dpa | 860.843239 | 820.4563722 | 840.6498056 | -0.068879122 |
| homeostatic | 9dpa | 26.75514109 | 34.46313449 | 30.60913779 | 0.365789468 |
| homeostatic | 9dpa | 36.89370033 | 74.71359866 | 55.80364949 | 1.018051197 |
| homeostatic | 9dpa | 229.4876419 | 189.7408222 | 209.614232 | -0.271536482 |
| homeostatic | 9dpa | 118.7954659 | 140.2396679 | 129.5175669 | 0.243665592 |
| homeostatic | 9dpa | 45.64677102 | 68.11623549 | 56.88150326 | 0.575243322 |
| homeostatic | 9dpa | 20.22704265 | 76.0419218 | 48.13448223 | 1.909061474 |
| homeostatic | 9dpa | 100.9338235 | 112.7922737 | 106.8630486 | 0.173467939 |
| homeostatic | 9dpa | 310.1406755 | 279.3230381 | 294.7318568 | -0.155765531 |
| homeostatic | 9dpa | 154.7845084 | 249.1647223 | 201.9746153 | 0.688060978 |
| homeostatic | 9dpa | 551.7526027 | 503.6857007 | 527.7191517 | -0.134855178 |
| homeostatic | 9dpa | 1832.544251 | 1691.810694 | 1762.177472 | -0.11408223 |
| homeostatic | 9dpa | 72.74019953 | 110.4472979 | 91.59374871 | 0.604126307 |
| homeostatic | 9dpa | 156.6126367 | 123.2423681 | 139.9275024 | -0.349909171 |
| homeostatic | 9dpa | 48.96101644 | 58.96886755 | 53.964942 | 0.271695185 |
| homeostatic | 9dpa | 66.24793059 | 77.61516346 | 71.93154702 | 0.226360102 |
| homeostatic | 9dpa | 28.5453332 | 42.30836936 | 35.42685128 | 0.564181448 |
| homeostatic | 9dpa | 78.94721003 | 64.7174404 | 71.83232521 | -0.280839947 |
| homeostatic | 9dpa | 126.6620714 | 43.35693518 | 85.0095033 | -1.54668612 |
| homeostatic | 9dpa | 2622.615515 | 2761.114906 | 2691.865211 | 0.07454112 |
| homeostatic | 9dpa | 19.39586831 | 5.031246204 | 12.21355726 | -1.952166173 |
| homeostatic | 9dpa | 31.54000505 | 37.33612625 | 34.43806565 | 0.243299642 |
| homeostatic | 9dpa | 397.8947583 | 350.8472223 | 374.3709903 | -0.17892867 |
| homeostatic | 9dpa | 22.99769946 | 44.74530737 | 33.87150342 | 0.960561605 |
| homeostatic | 9dpa | 28.06936756 | 21.74380024 | 24.9065839 | -0.371663679 |
| homeostatic | 9dpa | 85.02151267 | 71.73014363 | 78.37582815 | -0.249956141 |
| homeostatic | 9dpa | 320.8420009 | 273.2413485 | 297.0416747 | -0.22905122 |
| homeostatic | 9dpa | 112.9692356 | 100.4586167 | 106.7139261 | -0.178412568 |
| homeostatic | 9dpa | 23.82211696 | 32.44532428 | 28.13372062 | 0.45865191 |
| homeostatic | 9dpa | 48.75132836 | 27.28268937 | 38.01700886 | -0.840190526 |
| homeostatic | 9dpa | 353.0098974 | 377.0866283 | 365.0482628 | 0.096917518 |
| homeostatic | 9dpa | 31.88109821 | 41.08609661 | 36.48359741 | 0.378229405 |
| homeostatic | 9dpa | 42.04750117 | 80.25761709 | 61.15255913 | 0.930623276 |
| homeostatic | 9dpa | 39.97468206 | 14.6755884 | 27.32513523 | -1.43957406 |
| homeostatic | 9dpa | 1186.75118 | 992.9895169 | 1089.870348 | -0.257854751 |
| homeostatic | 9dpa | 60875.33391 | 69562.30037 | 65218.81714 | 0.192439309 |
| homeostatic | 9dpa | 93.83398806 | 77.20945011 | 85.52171908 | -0.283826738 |

| | | | | | |
|---|---|---|---|---|---|
| homeostatic | 9dpa | 686.8452393 | 737.4115724 | 712.1284059 | 0.103875804 |
| homeostatic | 9dpa | 71.20996907 | 45.47938004 | 58.34467456 | -0.646490708 |
| homeostatic | 9dpa | 8.703674987 | 49.01696733 | 28.86032116 | 2.492832106 |
| homeostatic | 9dpa | 198.1884077 | 278.3635255 | 238.2759666 | 0.489508875 |
| homeostatic | 9dpa | 94.34359501 | 104.7505731 | 99.54708404 | 0.146938092 |
| homeostatic | 9dpa | 156.3482464 | 55.52411613 | 105.9361813 | -1.492584976 |
| homeostatic | 9dpa | 40.39444391 | 49.02205655 | 44.70825023 | 0.282923752 |
| homeostatic | 9dpa | 65.50668082 | 74.96381782 | 70.23524932 | 0.200455028 |
| homeostatic | 9dpa | 59.96954569 | 130.2194717 | 95.09450868 | 1.118835202 |
| homeostatic | 9dpa | 469.8697993 | 359.5745305 | 414.7221649 | -0.387972611 |
| homeostatic | 9dpa | 248.5733154 | 207.157985 | 227.8656502 | -0.266590336 |
| homeostatic | 9dpa | 1302.762691 | 1555.659875 | 1429.211283 | 0.256415164 |
| homeostatic | 9dpa | 83.55770461 | 29.20003337 | 56.37886899 | -1.51981692 |
| homeostatic | 9dpa | 66.94758124 | 43.4096915 | 55.17863637 | -0.625871458 |
| homeostatic | 9dpa | 518.0564654 | 635.5305105 | 576.7934879 | 0.294239705 |
| homeostatic | 9dpa | 243.5341506 | 172.9151043 | 208.2246275 | -0.490998859 |
| homeostatic | 9dpa | 24938.44678 | 28868.95355 | 26903.70017 | 0.211150421 |
| homeostatic | 9dpa | 52.6209625 | 43.53232074 | 48.07664162 | -0.272403655 |
| homeostatic | 9dpa | 68.85246658 | 88.95543422 | 78.9039504 | 0.369507222 |
| homeostatic | 9dpa | 46.81371852 | 32.38612949 | 39.59992401 | -0.531473029 |
| homeostatic | 9dpa | 960.7168531 | 1161.237494 | 1060.977174 | 0.27365943 |
| homeostatic | 9dpa | 735.1433142 | 672.6678512 | 703.9055827 | -0.129279033 |
| homeostatic | 9dpa | 34.55819335 | 69.29545332 | 51.92682333 | 1.00472464 |
| homeostatic | 9dpa | 28.07664749 | 42.50837488 | 35.29251119 | 0.588951226 |
| homeostatic | 9dpa | 123.2690685 | 165.4121571 | 144.3406128 | 0.42439253 |
| homeostatic | 9dpa | 121.6457333 | 62.93096228 | 92.2883478 | -0.947853706 |
| homeostatic | 9dpa | 60.83382858 | 7.179563436 | 34.00669601 | -3.076872787 |
| homeostatic | 9dpa | 177.732027 | 107.2079771 | 142.4700021 | -0.730145567 |
| homeostatic | 9dpa | 9.39164599 | 34.04330846 | 21.71747723 | 1.860196779 |
| homeostatic | 9dpa | 64.60457909 | 47.19533535 | 55.89995722 | -0.442904694 |
| homeostatic | 9dpa | 2366.15645 | 6291.722919 | 4328.939685 | 1.410902123 |
| homeostatic | 9dpa | 99.1458642 | 87.34906997 | 93.24746708 | -0.183524777 |
| homeostatic | 9dpa | 33.37837015 | 43.3339315 | 38.35615082 | 0.360728274 |
| homeostatic | 9dpa | 127.0219096 | 260.61572 | 193.8188148 | 1.03687302 |
| homeostatic | 9dpa | 43.91640048 | 63.6669877 | 53.79169409 | 0.539196567 |
| homeostatic | 9dpa | 83.30000726 | 30.12648312 | 56.71324519 | -1.467499938 |
| homeostatic | 9dpa | 11.92537606 | 43.6308322 | 27.77810413 | 1.874342834 |
| homeostatic | 9dpa | 382.3983444 | 434.1073854 | 408.2528649 | 0.185436921 |
| homeostatic | 9dpa | 115.511446 | 83.53086499 | 99.52115548 | -0.466519075 |
| homeostatic | 9dpa | 62.76147177 | 21.60457366 | 42.18302272 | -1.541516695 |
| homeostatic | 9dpa | 440.9406602 | 469.5865836 | 455.2636219 | 0.090456334 |
| homeostatic | 9dpa | 50.48027477 | 43.35435545 | 46.91731511 | -0.219864822 |
| homeostatic | 9dpa | 118.4889791 | 471.9572907 | 295.2231349 | 1.99391812 |
| homeostatic | 9dpa | 89.41214695 | 115.4530192 | 102.4325831 | 0.37158627 |
| homeostatic | 9dpa | 81.08373634 | 53.38725465 | 67.2354955 | -0.603743958 |

| | | | | | |
|---|---|---|---|---|---|
| homeostatic | 9dpa | 37.51066076 | 45.88704856 | 41.69885466 | 0.294250472 |
| homeostatic | 9dpa | 29.27228661 | 82.51406685 | 55.89317673 | 1.496739873 |
| homeostatic | 9dpa | 105.8110432 | 134.3805937 | 120.0958185 | 0.35137624 |
| homeostatic | 9dpa | 174.8150615 | 148.1414754 | 161.4782684 | -0.235637966 |
| homeostatic | 9dpa | 197.9119556 | 224.9761548 | 211.4440552 | 0.181965743 |
| homeostatic | 9dpa | 104.5172509 | 143.8762624 | 124.1967567 | 0.457427866 |
| homeostatic | 9dpa | 77.53590757 | 47.40046552 | 62.46818654 | -0.706097541 |
| homeostatic | 9dpa | 71.44095657 | 39.65462604 | 55.5477913 | -0.851699314 |
| homeostatic | 9dpa | 75.67688771 | 118.0333419 | 96.8551148 | 0.642422429 |
| homeostatic | 9dpa | 524.4089139 | 381.5462571 | 452.9775855 | -0.458794848 |
| homeostatic | 9dpa | 79.0839181 | 66.05596375 | 72.56994092 | -0.251748357 |
| homeostatic | 9dpa | 81.61992735 | 65.251663 | 73.43579517 | -0.3135077 |
| homeostatic | 9dpa | 4550.497987 | 2704.476868 | 3627.487428 | -0.750592329 |
| homeostatic | 9dpa | 79.04104716 | 14.72092299 | 46.88098508 | -2.425431962 |
| homeostatic | 9dpa | 344.4744311 | 318.6897173 | 331.5820742 | -0.118158947 |
| homeostatic | 9dpa | 404.8036471 | 365.1056374 | 384.9546423 | -0.14798841 |
| homeostatic | 9dpa | 111.6971922 | 133.4241797 | 122.5606859 | 0.249090363 |
| homeostatic | 9dpa | 26.14804003 | 39.94257707 | 33.04530855 | 0.602067867 |
| homeostatic | 9dpa | 66.52649382 | 52.99657626 | 59.76153504 | -0.33357518 |
| homeostatic | 9dpa | 6.270053735 | 35.6415579 | 20.95580582 | 2.505134339 |
| homeostatic | 9dpa | 69.41880917 | 61.25029232 | 65.33455074 | -0.196481895 |
| homeostatic | 9dpa | 736.1548382 | 855.9921987 | 796.0735184 | 0.218404085 |
| homeostatic | 9dpa | 36.76407215 | 60.32730338 | 48.54568776 | 0.70651196 |
| homeostatic | 9dpa | 90.1299929 | 40.61119495 | 65.37059393 | -1.145687117 |
| homeostatic | 9dpa | 38.10320043 | 13.50247875 | 25.80283959 | -1.501461244 |
| homeostatic | 9dpa | 3859.395059 | 4139.146442 | 3999.27075 | 0.101756321 |
| homeostatic | 9dpa | 36.44755383 | 27.08501306 | 31.76628344 | -0.409253072 |
| homeostatic | 9dpa | 627.327904 | 703.3693283 | 665.3486162 | 0.164125545 |
| homeostatic | 9dpa | 117.8934495 | 59.51863593 | 88.70604272 | -0.98528919 |
| homeostatic | 9dpa | 288.6559252 | 244.1614835 | 266.4087044 | -0.240502169 |
| homeostatic | 9dpa | 2629.060796 | 2337.881142 | 2483.470969 | -0.168718976 |
| homeostatic | 9dpa | 45.34401826 | 5.342930929 | 25.3434746 | -3.077324687 |
| homeostatic | 9dpa | 39.13904559 | 51.81976742 | 45.4794065 | 0.414584835 |
| homeostatic | 9dpa | 88.82420463 | 70.44594533 | 79.63507498 | -0.342815129 |
| homeostatic | 9dpa | 2.480490924 | 21.35077906 | 11.91563499 | 3.09686395 |
| homeostatic | 9dpa | 132.2504127 | 115.7219887 | 123.9862007 | -0.191727191 |
| homeostatic | 9dpa | 9.813486336 | 39.06072377 | 24.43710505 | 1.993505197 |
| homeostatic | 9dpa | 309.9543407 | 258.8194744 | 284.3869075 | -0.25960958 |
| homeostatic | 9dpa | 40.47478923 | 19.17444469 | 29.82461696 | -1.081856997 |
| homeostatic | 9dpa | 15.30175378 | 84.06277205 | 49.68226291 | 2.458529016 |
| homeostatic | 9dpa | 219.8326163 | 186.3658467 | 203.0992315 | -0.240128063 |
| homeostatic | 9dpa | 28.52534564 | 56.47617975 | 42.5007627 | 0.986575204 |
| homeostatic | 9dpa | 73.2363221 | 85.14057159 | 79.18844684 | 0.208461737 |
| homeostatic | 9dpa | 24.57941006 | 90.59543577 | 57.58742292 | 1.879874864 |
| homeostatic | 9dpa | 96.16673757 | 44.06721566 | 70.11697661 | -1.125824749 |

| | | | | | |
|---|---|---|---|---|---|
| homeostatic | 9dpa | 14.97605366 | 56.25377679 | 35.61491522 | 1.911592085 |
| homeostatic | 9dpa | 115.0803528 | 86.63784273 | 100.8590978 | -0.405272499 |
| homeostatic | 9dpa | 113.7695152 | 69.39843462 | 91.58397491 | -0.715717062 |
| homeostatic | 9dpa | 40.77739157 | 33.98758133 | 37.38248645 | -0.270725467 |
| homeostatic | 9dpa | 176.2737237 | 203.3123765 | 189.7930501 | 0.213190733 |
| homeostatic | 9dpa | 369.9604793 | 422.4409119 | 396.2006956 | 0.192690012 |
| homeostatic | 9dpa | 26.71048368 | 74.50161333 | 50.6060485 | 1.4802922 |
| homeostatic | 9dpa | 20.6787523 | 40.1584971 | 30.4186247 | 0.957423809 |
| homeostatic | 9dpa | 20.2325284 | 75.03142493 | 47.63197666 | 1.891105073 |
| homeostatic | 9dpa | 143.912177 | 162.0605446 | 152.9863608 | 0.175939071 |
| homeostatic | 9dpa | 52.79934468 | 42.34617784 | 47.57276126 | -0.314357997 |
| homeostatic | 9dpa | 483.5402321 | 369.9384249 | 426.7393285 | -0.38452754 |
| homeostatic | 9dpa | 31.50488904 | 8.515296168 | 20.0100926 | -1.874312021 |
| homeostatic | 9dpa | 26.00208604 | 39.72411383 | 32.86309993 | 0.607370534 |
| homeostatic | 9dpa | 83.21377434 | 56.75775707 | 69.98576571 | -0.549967802 |
| homeostatic | 9dpa | 380.3613547 | 326.00715 | 353.1842524 | -0.226073312 |
| homeostatic | 9dpa | 557.8870635 | 588.8782971 | 573.3826803 | 0.076128226 |
| homeostatic | 9dpa | 34.22354278 | 26.43408181 | 30.3288123 | -0.383005337 |
| homeostatic | 9dpa | 109.0717562 | 229.097529 | 169.0846426 | 1.070403164 |
| homeostatic | 9dpa | 60.53750292 | 30.88377336 | 45.71063814 | -0.970804244 |
| homeostatic | 9dpa | 4056.339148 | 4470.13513 | 4263.237139 | 0.140657851 |
| homeostatic | 9dpa | 57.42770783 | 70.7874865 | 64.10759716 | 0.310003477 |
| homeostatic | 9dpa | 82.81462274 | 109.3686424 | 96.09163255 | 0.400504024 |
| homeostatic | 9dpa | 54.04075591 | 40.56915105 | 47.30495348 | -0.42074998 |
| homeostatic | 9dpa | 19.12045752 | 35.40868266 | 27.26457009 | 0.890046058 |
| homeostatic | 9dpa | 9.737479679 | 34.91110468 | 22.32429218 | 1.844393061 |
| homeostatic | 9dpa | 32.37981017 | 11.84755866 | 22.11368442 | -1.441093729 |
| homeostatic | 9dpa | 28.26589694 | 15.29295071 | 21.77942383 | -0.88655279 |
| homeostatic | 9dpa | 129.9161468 | 87.71577897 | 108.8159629 | -0.567725368 |
| homeostatic | 9dpa | 43.42416638 | 28.69142062 | 36.0577935 | -0.601438935 |
| homeostatic | 9dpa | 25.45923121 | 37.93575972 | 31.69749546 | 0.582623079 |
| homeostatic | 9dpa | 39.36437821 | 54.43216583 | 46.89827202 | 0.46451954 |
| homeostatic | 9dpa | 12.69943987 | 35.05083457 | 23.87513722 | 1.463957404 |
| homeostatic | 9dpa | 24.86213464 | 33.13541603 | 28.99877533 | 0.421702008 |
| homeostatic | 9dpa | 129.5535091 | 23.53106202 | 76.54228558 | -2.463428851 |
| homeostatic | 9dpa | 98.60430557 | 18.03029428 | 58.31729992 | -2.454511736 |
| homeostatic | 9dpa | 65.11025796 | 56.93902928 | 61.02464362 | -0.207452171 |
| homeostatic | 9dpa | 79.88524799 | 26.92252166 | 53.40388482 | -1.567981316 |
| homeostatic | 9dpa | 119.2491987 | 150.3527769 | 134.8009878 | 0.334416069 |
| homeostatic | 9dpa | 48.31015442 | 73.94284803 | 61.12650122 | 0.617258767 |
| homeostatic | 9dpa | 248.7434544 | 313.0420884 | 280.8927714 | 0.330284197 |
| homeostatic | 9dpa | 74.58525054 | 49.57637748 | 62.08081401 | -0.590047075 |
| homeostatic | 9dpa | 274.9245269 | 448.4987187 | 361.7116228 | 0.706068601 |
| homeostatic | 9dpa | 770.0253444 | 920.178614 | 845.1019792 | 0.255806038 |
| homeostatic | 9dpa | 19.98366986 | 75.35974552 | 47.67170769 | 1.915512552 |

| | | | | | |
|---|---|---|---|---|---|
| homeostatic | 9dpa | 4.284484322 | 23.43916809 | 13.8618262 | 2.446010446 |
| homeostatic | 9dpa | 131.6321117 | 170.7508649 | 151.1914883 | 0.376762049 |
| homeostatic | 9dpa | 57.18301898 | 86.39323816 | 71.78812857 | 0.596237212 |
| homeostatic | 9dpa | 72.73803455 | 50.56545658 | 61.65174556 | -0.525498573 |
| homeostatic | 9dpa | 9841.426296 | 11102.11928 | 10471.77279 | 0.174016897 |
| homeostatic | 9dpa | 1959.562436 | 2331.680114 | 2145.621275 | 0.250536518 |
| homeostatic | 9dpa | 42.83663699 | 52.04556001 | 47.4410985 | 0.278624682 |
| homeostatic | 9dpa | 32.56440445 | 49.07625231 | 40.82032838 | 0.590333888 |
| homeostatic | 9dpa | 44.61188014 | 34.10197366 | 39.3569269 | -0.383985415 |
| homeostatic | 9dpa | 125.6861795 | 142.279581 | 133.9828802 | 0.175195429 |
| homeostatic | 9dpa | 167.1925228 | 121.8211648 | 144.5068438 | -0.459094323 |
| homeostatic | 9dpa | 203.1330737 | 174.5037647 | 188.8184192 | -0.216492696 |
| homeostatic | 9dpa | 28.39704809 | 109.1302674 | 68.76365777 | 1.942503695 |
| homeostatic | 9dpa | 1524.007894 | 1691.909901 | 1607.958897 | 0.15120842 |
| homeostatic | 9dpa | 53.80209149 | 34.16650991 | 43.9843007 | -0.663730528 |
| homeostatic | 9dpa | 26.61913956 | 73.88102485 | 50.2500822 | 1.470609932 |
| homeostatic | 9dpa | 266.5961965 | 235.3431425 | 250.9696695 | -0.174022862 |
| homeostatic | 9dpa | 44.33045771 | 25.61467014 | 34.97256392 | -0.798228056 |
| homeostatic | 9dpa | 113.8359001 | 104.037004 | 108.9364521 | -0.127580295 |
| homeostatic | 9dpa | 122.6494125 | 92.43599787 | 107.5427052 | -0.401155325 |
| homeostatic | 9dpa | 67.71654305 | 55.450995 | 61.58376902 | -0.301120449 |
| homeostatic | 9dpa | 160.389466 | 136.1738507 | 148.2816583 | -0.232380162 |
| homeostatic | 9dpa | 92.19123617 | 106.9125242 | 99.55188017 | 0.215139447 |
| homeostatic | 9dpa | 15.55944307 | 80.15723017 | 47.85833662 | 2.363164238 |
| homeostatic | 9dpa | 67.62326809 | 8.181362985 | 37.90231554 | -3.041839944 |
| homeostatic | 9dpa | 675.6057295 | 629.6960635 | 652.6508965 | -0.09979853 |
| homeostatic | 9dpa | 267.7003061 | 202.5987234 | 235.1495148 | -0.40036412 |
| homeostatic | 9dpa | 118.1478613 | 53.67352262 | 85.91069194 | -1.136930444 |
| homeostatic | 9dpa | 73.21118061 | 92.12149172 | 82.66633616 | 0.327432199 |
| homeostatic | 9dpa | 47.49761749 | 5.676864112 | 26.5872408 | -3.057675978 |
| homeostatic | 9dpa | 796.8057593 | 860.4951848 | 828.650472 | 0.113910447 |
| homeostatic | 9dpa | 352.8604469 | 242.1345612 | 297.4975041 | -0.543362653 |
| homeostatic | 9dpa | 11.40676191 | 59.11461629 | 35.2606891 | 2.375354463 |
| homeostatic | 9dpa | 987.0375515 | 1077.596161 | 1032.316856 | 0.126390778 |
| homeostatic | 9dpa | 284.8383356 | 317.9631318 | 301.4007337 | 0.158739131 |
| homeostatic | 9dpa | 132.6865549 | 160.6395911 | 146.663073 | 0.277668014 |
| homeostatic | 9dpa | 116.7892287 | 127.5240038 | 122.1566163 | 0.120762195 |
| homeostatic | 9dpa | 376.101594 | 349.9170264 | 363.0093102 | -0.107328334 |
| homeostatic | 9dpa | 2246.10604 | 1915.404583 | 2080.755312 | -0.22925542 |
| homeostatic | 9dpa | 41.37072572 | 54.2738202 | 47.82227296 | 0.394407875 |
| homeostatic | 9dpa | 135.7999594 | 171.5848649 | 153.6924122 | 0.334602989 |
| homeostatic | 9dpa | 55.20218004 | 46.79231348 | 50.99724676 | -0.239465688 |
| homeostatic | 9dpa | 23.20569749 | 30.29225655 | 26.74897702 | 0.371386644 |
| homeostatic | 9dpa | 107.660147 | 122.4195725 | 115.0398598 | 0.190694913 |
| homeostatic | 9dpa | 128.8398227 | 108.7497867 | 118.7948047 | -0.2441998 |

| | | | | | |
|---|---|---|---|---|---|
| homeostatic | 9dpa | 60.69127186 | 7.323484916 | 34.00737839 | -3.050654652 |
| homeostatic | 9dpa | 237.6657235 | 282.0749955 | 259.8703595 | 0.249775223 |
| homeostatic | 9dpa | 6011.821963 | 5407.514921 | 5709.668442 | -0.152776351 |
| homeostatic | 9dpa | 33.0106956 | 23.31878374 | 28.16473967 | -0.504054904 |
| homeostatic | 9dpa | 519.5608792 | 487.3513962 | 503.4561377 | -0.095116406 |
| homeostatic | 9dpa | 197.0762015 | 182.8277803 | 189.9519909 | -0.102528496 |
| homeostatic | 9dpa | 464.8313338 | 534.3218045 | 499.5765692 | 0.201044477 |
| homeostatic | 9dpa | 2314.371772 | 1851.397747 | 2082.884759 | -0.322345994 |
| homeostatic | 9dpa | 33.66385832 | 125.8601981 | 79.76202821 | 1.903458182 |
| homeostatic | 9dpa | 11442.84785 | 14194.16819 | 12818.50802 | 0.310920705 |
| homeostatic | 9dpa | 91.43936477 | 17.36452552 | 54.40194514 | -2.392643697 |
| homeostatic | 9dpa | 49.42298298 | 13.23136258 | 31.32717278 | -1.901425038 |
| homeostatic | 9dpa | 1159.138734 | 934.9374275 | 1047.038081 | -0.309325362 |
| homeostatic | 9dpa | 38.77868028 | 80.65678164 | 59.71773096 | 1.054116839 |
| homeostatic | 9dpa | 163.3964116 | 150.8120527 | 157.1042321 | -0.108869668 |
| homeostatic | 9dpa | 67.89159906 | 33.20103597 | 50.54631751 | -1.032613536 |
| homeostatic | 9dpa | 67.89159906 | 33.20103597 | 50.54631751 | -1.032613536 |
| homeostatic | 9dpa | 67.89159906 | 33.20103597 | 50.54631751 | -1.032613536 |
| homeostatic | 9dpa | 67.89159906 | 33.20103597 | 50.54631751 | -1.032613536 |
| homeostatic | 9dpa | 41.40915396 | 32.3312116 | 36.87018278 | -0.356362588 |
| homeostatic | 9dpa | 98.01573139 | 202.4529839 | 150.2343577 | 1.047003284 |
| homeostatic | 9dpa | 7.490667375 | 40.32433871 | 23.90750304 | 2.428368379 |
| homeostatic | 9dpa | 121.2703531 | 95.38248681 | 108.3264199 | -0.344356562 |
| homeostatic | 9dpa | 101.8049286 | 49.01181833 | 75.40837345 | -1.054036771 |
| homeostatic | 9dpa | 96.16917116 | 18.19059156 | 57.17988136 | -2.402238183 |
| homeostatic | 9dpa | 46.39972581 | 63.65641905 | 55.02807243 | 0.45361787 |
| homeostatic | 9dpa | 28.17138461 | 56.52297032 | 42.34717747 | 1.00272534 |
| homeostatic | 9dpa | 190.7476932 | 140.0666316 | 165.4071624 | -0.443996696 |
| homeostatic | 9dpa | 64.52543553 | 38.60003258 | 51.56273405 | -0.741101446 |
| homeostatic | 9dpa | 51.74532765 | 65.75317751 | 58.74925258 | 0.345513509 |
| homeostatic | 9dpa | 48.62068863 | 40.29546903 | 44.45807883 | -0.271249918 |
| homeostatic | 9dpa | 787.2219538 | 829.6822208 | 808.4520873 | 0.077247806 |
| homeostatic | 9dpa | 615.0493548 | 428.6908354 | 521.8700951 | -0.520738375 |
| homeostatic | 9dpa | 146.4242894 | 162.6143214 | 154.5193054 | 0.154245015 |
| homeostatic | 9dpa | 232.3069079 | 81.8252976 | 157.0661028 | -1.505278076 |
| homeostatic | 9dpa | 179.6019674 | 219.9278065 | 199.764887 | 0.292052416 |
| homeostatic | 9dpa | 234.5845349 | 153.5965084 | 194.0905217 | -0.612686649 |
| homeostatic | 9dpa | 63.03289794 | 73.04711957 | 68.04000876 | 0.199615789 |
| homeostatic | 9dpa | 45.37738107 | 64.9972862 | 55.18733363 | 0.515949908 |
| homeostatic | 9dpa | 7112.583658 | 7508.578531 | 7310.581095 | 0.078167089 |
| homeostatic | 9dpa | 63.59832531 | 89.91540698 | 76.75686614 | 0.501011831 |
| homeostatic | 9dpa | 42.50012741 | 34.97298512 | 38.73655627 | -0.286066038 |
| homeostatic | 9dpa | 26.04649372 | 70.83138815 | 48.43894093 | 1.445261205 |
| homeostatic | 9dpa | 549.0090077 | 622.6914577 | 585.8502327 | 0.183134716 |
| homeostatic | 9dpa | 27.22004624 | 56.95834125 | 42.08919375 | 1.065699571 |

| | | | | | |
|---|---|---|---|---|---|
| homeostatic | 9dpa | 23.35045036 | 44.82927516 | 34.08986276 | 0.94410815 |
| homeostatic | 9dpa | 89.64985202 | 191.4506039 | 140.550228 | 1.094909917 |
| homeostatic | 9dpa | 147.9074382 | 132.198429 | 140.0529336 | -0.17020012 |
| homeostatic | 9dpa | 55.09308882 | 38.93939394 | 47.01624138 | -0.511947984 |
| homeostatic | 9dpa | 268.1973937 | 245.0118847 | 256.6046392 | -0.127901522 |
| homeostatic | 9dpa | 466.170984 | 507.6575467 | 486.9142654 | 0.127539294 |
| homeostatic | 9dpa | 62.68987795 | 43.01135786 | 52.8506179 | -0.553349392 |
| homeostatic | 9dpa | 128.3854194 | 60.64203607 | 94.51372772 | -1.083697377 |
| homeostatic | 9dpa | 23.53975368 | 29.80747146 | 26.67361257 | 0.335513582 |
| homeostatic | 9dpa | 256.6611063 | 295.8212404 | 276.2411733 | 0.207125641 |
| homeostatic | 9dpa | 104.0089696 | 87.24279247 | 95.62588104 | -0.260246451 |
| homeostatic | 9dpa | 38.45085746 | 55.90293566 | 47.17689656 | 0.542331824 |
| homeostatic | 9dpa | 168.3811613 | 185.4187544 | 176.8999579 | 0.146204055 |
| homeostatic | 9dpa | 65.25243092 | 57.21670414 | 61.23456753 | -0.194245177 |
| homeostatic | 9dpa | 32.35997975 | 48.48140935 | 40.42069455 | 0.582579346 |
| homeostatic | 9dpa | 545.8734458 | 588.4559037 | 567.1646747 | 0.112354053 |
| homeostatic | 9dpa | 104.4862961 | 27.5494876 | 66.01789184 | -1.919565676 |
| homeostatic | 9dpa | 407.2011534 | 458.8711853 | 433.0361694 | 0.170460904 |
| homeostatic | 9dpa | 40.98393881 | 33.33626617 | 37.16010249 | -0.300648364 |
| homeostatic | 9dpa | 105.4361175 | 70.91001886 | 88.1730682 | -0.575343909 |
| homeostatic | 9dpa | 37.02796848 | 26.90484518 | 31.96640683 | -0.440633604 |
| homeostatic | 9dpa | 65.44880736 | 83.85095174 | 74.64987955 | 0.356260685 |
| homeostatic | 9dpa | 59.61081864 | 45.91747069 | 52.76414466 | -0.377773368 |
| homeostatic | 9dpa | 126.5699049 | 97.23740548 | 111.9036552 | -0.386607594 |
| homeostatic | 9dpa | 35.79244744 | 17.93926449 | 26.86585597 | -1.005274009 |
| homeostatic | 9dpa | 20.73800245 | 112.0265908 | 66.38229664 | 2.433285859 |
| homeostatic | 9dpa | 146.6040643 | 198.3447179 | 172.4743911 | 0.438215208 |
| homeostatic | 9dpa | 34.54412618 | 47.58102337 | 41.06257478 | 0.459204255 |
| homeostatic | 9dpa | 146.9184617 | 187.0578091 | 166.9881354 | 0.350334805 |
| homeostatic | 9dpa | 595.5176693 | 680.9245426 | 638.221106 | 0.192014127 |
| homeostatic | 9dpa | 167.0866602 | 213.5365266 | 190.3115934 | 0.354850423 |
| homeostatic | 9dpa | 46.63452767 | 8.977175058 | 27.80585136 | -2.376821852 |
| homeostatic | 9dpa | 141.170553 | 130.7734626 | 135.9720078 | -0.114102235 |
| homeostatic | 9dpa | 58.71063144 | 39.72474415 | 49.21768779 | -0.564307142 |
| homeostatic | 9dpa | 51.10209372 | 43.77792861 | 47.44001117 | -0.207442777 |
| homeostatic | 9dpa | 22.94077425 | 32.6764036 | 27.80858892 | 0.517049941 |
| homeostatic | 9dpa | 63.93375135 | 7.795967814 | 35.86485958 | -3.035288005 |
| homeostatic | 9dpa | 177.1948711 | 147.4960008 | 162.3454359 | -0.265463857 |
| homeostatic | 9dpa | 23.18480954 | 56.81647511 | 40.00064233 | 1.293598644 |
| homeostatic | 9dpa | 47.27644009 | 36.88474559 | 42.08059284 | -0.349526721 |
| homeostatic | 9dpa | 24.34055973 | 48.91160375 | 36.62608174 | 1.004972835 |
| homeostatic | 9dpa | 25.98458055 | 36.1315737 | 31.05807713 | 0.478669112 |
| homeostatic | 9dpa | 40.81595728 | 26.85838815 | 33.83717271 | -0.605386778 |
| homeostatic | 9dpa | 223.5403071 | 99.09710692 | 161.318707 | -1.173156921 |
| homeostatic | 9dpa | 105.1110824 | 75.7837086 | 90.4473955 | -0.468852999 |

| | | | | | |
|---|---|---|---|---|---|
| homeostatic | 9dpa | 15.19561012 | 28.00789349 | 21.60175181 | 0.885139462 |
| homeostatic | 9dpa | 101.6264716 | 111.2700408 | 106.4482562 | 0.141890982 |
| homeostatic | 9dpa | 66.53851115 | 34.10636553 | 50.32243834 | -0.95878791 |
| homeostatic | 9dpa | 185.2639194 | 145.7515554 | 165.5077374 | -0.348067622 |
| homeostatic | 9dpa | 67.39373209 | 74.96805383 | 71.18089296 | 0.167831842 |
| homeostatic | 9dpa | 48.19126956 | 95.44147297 | 71.81637127 | 0.98539309 |
| homeostatic | 9dpa | 471.9364368 | 384.3210791 | 428.128758 | -0.297005489 |
| homeostatic | 9dpa | 88.47148869 | 121.0517905 | 104.7616396 | 0.446828328 |
| homeostatic | 9dpa | 69.89417996 | 59.30473061 | 64.59945528 | -0.24624436 |
| homeostatic | 9dpa | 26.15289388 | 37.32266626 | 31.73778007 | 0.50087649 |
| homeostatic | 9dpa | 86.09157303 | 55.25453532 | 70.67305418 | -0.637498762 |
| homeostatic | 9dpa | 27.06742142 | 15.39311421 | 21.23026781 | -0.809446698 |
| homeostatic | 9dpa | 82.23561466 | 15.8618262 | 49.04872043 | -2.369860375 |
| homeostatic | 9dpa | 261.0993485 | 214.0219403 | 237.5606444 | -0.287837337 |
| homeostatic | 9dpa | 173.1580195 | 83.31538916 | 128.2367043 | -1.054245855 |
| homeostatic | 9dpa | 13.15776019 | 35.08338249 | 24.12057134 | 1.409483728 |
| homeostatic | 9dpa | 79.39870302 | 91.36282474 | 85.38076388 | 0.203211698 |
| homeostatic | 9dpa | 62.61146953 | 47.06635918 | 54.83891435 | -0.418430869 |
| homeostatic | 9dpa | 31.51198182 | 67.02960355 | 49.27079268 | 1.090609757 |
| homeostatic | 9dpa | 120.4947378 | 99.82618516 | 110.1604615 | -0.27671533 |
| homeostatic | 9dpa | 157.0559851 | 128.7698004 | 142.9128927 | -0.291296458 |
| homeostatic | 9dpa | 328.1714847 | 95.92934539 | 212.050415 | -1.774724863 |
| homeostatic | 9dpa | 197.4781657 | 219.2128053 | 208.3454855 | 0.156695648 |
| homeostatic | 9dpa | 132.7701521 | 88.34746924 | 110.5588107 | -0.587308226 |
| homeostatic | 9dpa | 466.4989502 | 354.5105192 | 410.5047347 | -0.397916416 |
| homeostatic | 9dpa | 70.39519648 | 61.6148096 | 66.00500304 | -0.204273487 |
| homeostatic | 9dpa | 14.85435654 | 33.19731318 | 24.02583486 | 1.161132807 |
| homeostatic | 9dpa | 41.02233926 | 29.95852324 | 35.49043125 | -0.445915321 |
| homeostatic | 9dpa | 39.33341941 | 29.89457219 | 34.6139958 | -0.384567633 |
| homeostatic | 9dpa | 32.95411644 | 41.28761597 | 37.12086621 | 0.322505686 |
| homeostatic | 9dpa | 2933.393688 | 3054.13503 | 2993.764359 | 0.059341378 |
| homeostatic | 9dpa | 61.58111577 | 108.6880141 | 85.13456492 | 0.82164796 |
| homeostatic | 9dpa | 134.6459718 | 91.04064147 | 112.8433066 | -0.559663674 |
| homeostatic | 9dpa | 29.56081471 | 5.500767745 | 17.53079123 | -2.436115277 |
| homeostatic | 9dpa | 90.32978352 | 33.0761491 | 61.70296631 | -1.446837563 |
| homeostatic | 9dpa | 318.5342316 | 269.5527618 | 294.0434967 | -0.237442894 |
| homeostatic | 9dpa | 30.57492797 | 16.18309493 | 23.37901145 | -0.912928871 |
| homeostatic | 9dpa | 291.7844968 | 318.0683587 | 304.9264277 | 0.128191042 |
| homeostatic | 9dpa | 151.1843258 | 234.5222443 | 192.853285 | 0.634373161 |
| homeostatic | 9dpa | 143.3387571 | 118.8341912 | 131.0864741 | -0.277722404 |
| homeostatic | 9dpa | 281.6797133 | 134.0338691 | 207.8567912 | -1.072331548 |
| homeostatic | 9dpa | 29.93719662 | 24.49988601 | 27.21854131 | -0.276929316 |
| homeostatic | 9dpa | 42.49863982 | 8.348329577 | 25.4234847 | -2.339589771 |
| homeostatic | 9dpa | 30.47498094 | 63.84285678 | 47.15891886 | 1.064923551 |
| homeostatic | 9dpa | 314.6991532 | 357.5814965 | 336.1403248 | 0.188406195 |

| | | | | | |
|---|---|---|---|---|---|
| homeostatic | 9dpa | 10.37296204 | 84.4555 | 47.41423102 | 3.02318716 |
| homeostatic | 9dpa | 4.417131185 | 23.22098915 | 13.81906017 | 2.394687459 |
| homeostatic | 9dpa | 7281.608625 | 7689.669156 | 7485.638891 | 0.078280395 |
| homeostatic | 9dpa | 174.0352304 | 75.88617179 | 124.9607011 | -1.1985908 |
| homeostatic | 9dpa | 89.88555862 | 193.357088 | 141.6213233 | 1.105028828 |
| homeostatic | 9dpa | 43.51276639 | 29.1065304 | 36.30964839 | -0.570467338 |
| homeostatic | 9dpa | 402.2251567 | 464.9883765 | 433.6067666 | 0.210925685 |
| homeostatic | 9dpa | 16.58355552 | 29.99527111 | 23.28941332 | 0.852046581 |
| homeostatic | 9dpa | 34.85673212 | 25.58930259 | 30.22301735 | -0.45112012 |
| homeostatic | 9dpa | 32.70611061 | 20.1507743 | 26.42844246 | -0.699241212 |
| homeostatic | 9dpa | 9.459265974 | 76.80232818 | 43.13079708 | 3.021998834 |
| homeostatic | 9dpa | 24.76845022 | 91.0843419 | 57.92639606 | 1.879178541 |
| homeostatic | 9dpa | 22.83788789 | 48.13249352 | 35.4851907 | 1.075350273 |
| homeostatic | 9dpa | 97.83891679 | 118.3050078 | 108.0719623 | 0.271613234 |
| homeostatic | 9dpa | 65.82162988 | 18.33083885 | 42.07623437 | -1.84016528 |
| homeostatic | 9dpa | 185.5672322 | 119.0111324 | 152.2891823 | -0.643469695 |
| homeostatic | 9dpa | 33.0521835 | 44.99829667 | 39.02524008 | 0.439451147 |
| homeostatic | 9dpa | 31.52440779 | 50.46934546 | 40.99687663 | 0.674260027 |
| homeostatic | 9dpa | 361.9829233 | 305.3240249 | 333.6534741 | -0.244453037 |
| homeostatic | 9dpa | 13.81475096 | 51.14119262 | 32.47797179 | 1.886013581 |
| homeostatic | 9dpa | 59.0051 | 11.00762201 | 35.006361 | -2.423982112 |
| homeostatic | 9dpa | 109.2102798 | 20.55300605 | 64.88164293 | -2.409638505 |
| homeostatic | 9dpa | 50.68052019 | 44.06275219 | 47.37163619 | -0.207333438 |
| homeostatic | 9dpa | 18.66273687 | 50.32874278 | 34.49573983 | 1.431909052 |
| homeostatic | 9dpa | 21.84847363 | 33.53351926 | 27.69099645 | 0.622048483 |
| homeostatic | 9dpa | 23.74014569 | 36.35811688 | 30.04913128 | 0.612036092 |
| homeostatic | 9dpa | 28.53598178 | 14.07483108 | 21.30540643 | -1.03105171 |
| homeostatic | 9dpa | 32.50716699 | 26.93986235 | 29.72351467 | -0.274899491 |
| homeostatic | 9dpa | 235.2108831 | 327.8375257 | 281.5242044 | 0.478146923 |
| homeostatic | 9dpa | 38.00235018 | 28.16388304 | 33.08311661 | -0.423697937 |
| homeostatic | 9dpa | 159.5079232 | 326.0124871 | 242.7602051 | 1.031394304 |
| homeostatic | 9dpa | 98.70206613 | 149.5243134 | 124.1131898 | 0.598229893 |
| homeostatic | 9dpa | 54.63472847 | 20.68469247 | 37.65971047 | -1.398027353 |
| homeostatic | 9dpa | 657.1452257 | 695.6451482 | 676.395187 | 0.081373837 |
| homeostatic | 9dpa | 588.2212242 | 546.4394103 | 567.3303172 | -0.108112805 |
| homeostatic | 9dpa | 58.40967584 | 11.16759675 | 34.7886363 | -2.387878265 |
| homeostatic | 9dpa | 1637.15897 | 1327.71732 | 1482.438145 | -0.301799483 |
| homeostatic | 9dpa | 3065.549245 | 3268.351517 | 3166.950381 | 0.092528816 |
| homeostatic | 9dpa | 307.0015337 | 262.1372239 | 284.5693788 | -0.228811389 |
| homeostatic | 9dpa | 1225.68587 | 1120.474545 | 1173.080208 | -0.12811997 |
| homeostatic | 9dpa | 518.6577395 | 614.4410795 | 566.5494095 | 0.242679519 |
| homeostatic | 9dpa | 72.3660596 | 36.0561839 | 54.21112175 | -1.004189289 |
| homeostatic | 9dpa | 56.31051723 | 36.58733805 | 46.44892764 | -0.622096846 |
| homeostatic | 9dpa | 45.45698883 | 16.72412305 | 31.09055594 | -1.443838734 |
| homeostatic | 9dpa | 289.9733191 | 264.7471905 | 277.3602548 | -0.129763564 |

| | | | | | |
|---|---|---|---|---|---|
| homeostatic | 9dpa | 212.7507514 | 254.8154067 | 233.7830791 | 0.257184469 |
| homeostatic | 9dpa | 183.1974258 | 206.8376321 | 195.017529 | 0.177510156 |
| homeostatic | 9dpa | 20.88590429 | 45.04117377 | 32.96353903 | 1.106976318 |
| homeostatic | 9dpa | 20.76765309 | 40.64105171 | 30.7043524 | 0.970391946 |
| homeostatic | 9dpa | 54.05225281 | 64.00884803 | 59.03055042 | 0.249017274 |
| homeostatic | 9dpa | 212.0796804 | 558.1656422 | 385.1226613 | 1.396166423 |
| homeostatic | 9dpa | 73.74774409 | 61.29964069 | 67.52369239 | -0.274153645 |
| homeostatic | 9dpa | 81.66475443 | 147.1209192 | 114.3928368 | 0.847536827 |
| homeostatic | 9dpa | 27.47068184 | 56.02223024 | 41.74645604 | 1.026473076 |
| homeostatic | 9dpa | 236.1595009 | 270.7572572 | 253.4583791 | 0.195631291 |
| homeostatic | 9dpa | 20.46455659 | 28.568973 | 24.51676479 | 0.486242865 |
| homeostatic | 9dpa | 76.02736761 | 53.76160758 | 64.8944876 | -0.498891094 |
| homeostatic | 9dpa | 7608.678229 | 8241.766189 | 7925.222209 | 0.115534155 |
| homeostatic | 9dpa | 324.9731979 | 278.5175867 | 301.7453923 | -0.22645215 |
| homeostatic | 9dpa | 30.09391132 | 3.673265014 | 16.88358817 | -3.023322124 |
| homeostatic | 9dpa | 33.96148639 | 55.38143301 | 44.6714597 | 0.702068189 |
| homeostatic | 9dpa | 38.86976749 | 32.02544959 | 35.44760854 | -0.266221467 |
| homeostatic | 9dpa | 158.987701 | 202.618968 | 180.8033345 | 0.34943025 |
| homeostatic | 9dpa | 394.0230709 | 293.9167957 | 343.9699333 | -0.423639565 |
| homeostatic | 9dpa | 31.49861935 | 25.22120479 | 28.35991207 | -0.317782819 |
| homeostatic | 9dpa | 120.9752135 | 106.6739994 | 113.8246064 | -0.19269238 |
| homeostatic | 9dpa | 637.0817452 | 699.2810876 | 668.1814164 | 0.134563131 |
| homeostatic | 9dpa | 129.3708397 | 58.81237031 | 94.09160498 | -1.139576394 |
| homeostatic | 9dpa | 911.600848 | 494.0530344 | 702.8269412 | -0.884029266 |
| homeostatic | 9dpa | 234.8585141 | 218.551423 | 226.7049686 | -0.103072538 |
| homeostatic | 9dpa | 851.7552898 | 811.196886 | 831.4760879 | -0.068316988 |
| homeostatic | 9dpa | 100.8150668 | 81.53637533 | 91.17572105 | -0.31353589 |
| homeostatic | 9dpa | 1156.769594 | 1085.690667 | 1121.23013 | -0.093181388 |
| homeostatic | 9dpa | 38.41466113 | 31.78144793 | 35.09805453 | -0.289928165 |
| homeostatic | 9dpa | 58.19488439 | 80.89057748 | 69.54273094 | 0.472984754 |
| homeostatic | 9dpa | 802.2425623 | 732.1977186 | 767.2201404 | -0.128454539 |
| homeostatic | 9dpa | 72.99256562 | 53.48160705 | 63.23708634 | -0.453623163 |
| homeostatic | 9dpa | 277.6695325 | 244.924184 | 261.2968582 | -0.186417337 |
| homeostatic | 9dpa | 67.53246165 | 12.94425987 | 40.23836076 | -2.384101711 |
| homeostatic | 9dpa | 48.12269038 | 97.11930042 | 72.6209954 | 1.011751747 |
| homeostatic | 9dpa | 28.71466379 | 7.866635002 | 18.2906494 | -1.871013722 |
| homeostatic | 9dpa | 83.78654534 | 41.99207082 | 62.88930808 | -0.999081966 |
| homeostatic | 9dpa | 39.09562778 | 144.2317721 | 91.66369993 | 1.882658189 |
| homeostatic | 9dpa | 125.5411125 | 159.0193009 | 142.2802067 | 0.344443767 |
| homeostatic | 9dpa | 215.5068037 | 200.8349292 | 208.1708664 | -0.102050534 |
| homeostatic | 9dpa | 101.235537 | 88.73145707 | 94.98349706 | -0.188174403 |
| homeostatic | 9dpa | 45.84092378 | 56.73967714 | 51.29030046 | 0.312614044 |
| homeostatic | 9dpa | 128.1373425 | 57.36012825 | 92.74873538 | -1.161009473 |
| homeostatic | 9dpa | 60.09763995 | 80.12538518 | 70.11151256 | 0.413150605 |
| homeostatic | 9dpa | 34.5545336 | 42.43291348 | 38.49372354 | 0.302439913 |

| | | | | | |
|---|---|---|---|---|---|
| homeostatic | 9dpa | 141.511499 | 85.17060627 | 113.3410526 | -0.735973146 |
| homeostatic | 9dpa | 97.91629724 | 25.69871642 | 61.80750683 | -1.927396877 |
| homeostatic | 9dpa | 56.26219309 | 10.85282845 | 33.55751077 | -2.367923518 |
| homeostatic | 9dpa | 31.01392581 | 23.08999766 | 27.05196174 | -0.438836946 |
| homeostatic | 9dpa | 11.54039277 | 42.42013289 | 26.98026283 | 1.877841221 |
| homeostatic | 9dpa | 41.61544711 | 49.25204768 | 45.43374739 | 0.233245289 |
| homeostatic | 9dpa | 192.4542486 | 174.7174752 | 183.5858619 | -0.140878658 |
| homeostatic | 9dpa | 33.22922039 | 20.07053075 | 26.64987557 | -0.723092019 |
| homeostatic | 9dpa | 81.56845525 | 41.86573527 | 61.71709526 | -0.964075181 |
| homeostatic | 9dpa | 45.81034931 | 70.97056072 | 58.39045501 | 0.631997662 |
| homeostatic | 9dpa | 3760.497834 | 3929.936698 | 3845.217266 | 0.064625635 |
| homeostatic | 9dpa | 1250.93324 | 1440.88137 | 1345.907305 | 0.203781132 |
| homeostatic | 9dpa | 2824.918087 | 2640.028405 | 2732.473246 | -0.098102202 |
| homeostatic | 9dpa | 130.3956944 | 93.36232845 | 111.8790114 | -0.482013374 |
| homeostatic | 9dpa | 54.74128994 | 32.61167795 | 43.67648395 | -0.747101305 |
| homeostatic | 9dpa | 242.9347424 | 270.6880854 | 256.8114139 | 0.15660579 |
| homeostatic | 9dpa | 65.08483371 | 50.48119413 | 57.78301392 | -0.377188051 |
| homeostatic | 9dpa | 1406.806583 | 1323.768902 | 1365.287742 | -0.087246412 |
| homeostatic | 9dpa | 27416.01346 | 25952.6072 | 26684.31033 | -0.079216204 |
| homeostatic | 9dpa | 155.5118706 | 132.5210563 | 144.0164635 | -0.232160275 |
| homeostatic | 9dpa | 189.2992657 | 37.93534444 | 113.6173051 | -2.318451133 |
| homeostatic | 9dpa | 32.85929679 | 11.83115173 | 22.34522426 | -1.478335331 |
| homeostatic | 9dpa | 30.13993746 | 22.88208072 | 26.51100909 | -0.395743805 |
| homeostatic | 9dpa | 456.4228596 | 638.2092591 | 547.3160594 | 0.482935393 |
| homeostatic | 9dpa | 221.5609918 | 242.9254223 | 232.243207 | 0.129411417 |
| homeostatic | 9dpa | 699.742338 | 621.8682724 | 660.8053052 | -0.171333772 |
| homeostatic | 9dpa | 102.7406945 | 64.8588864 | 83.79979044 | -0.659845034 |
| homeostatic | 9dpa | 37.47250369 | 74.08915764 | 55.78083067 | 0.98627104 |
| homeostatic | 9dpa | 8.574431124 | 44.29010052 | 26.43226582 | 2.36812019 |
| homeostatic | 9dpa | 486.9630704 | 514.2252989 | 500.5941846 | 0.080767573 |
| homeostatic | 9dpa | 40.90308506 | 47.57811038 | 44.24059772 | 0.214238554 |
| homeostatic | 9dpa | 20.01840532 | 42.42008462 | 31.21924497 | 1.084453751 |
| homeostatic | 9dpa | 399.0444982 | 523.6333331 | 461.3389157 | 0.390946503 |
| homeostatic | 9dpa | 930.0078761 | 850.2518843 | 890.1298802 | -0.131235198 |
| homeostatic | 9dpa | 73.28344433 | 50.47832838 | 61.88088635 | -0.534114509 |
| homeostatic | 9dpa | 306.7814083 | 348.4114799 | 327.5964441 | 0.186663612 |
| homeostatic | 9dpa | 22.39978609 | 29.53094747 | 25.96536678 | 0.409007929 |
| homeostatic | 9dpa | 18.41195616 | 29.95685537 | 24.18440576 | 0.696910417 |
| homeostatic | 9dpa | 91.40781435 | 103.2023814 | 97.30509788 | 0.184523121 |
| homeostatic | 9dpa | 53.4014354 | 66.81108135 | 60.10625837 | 0.313705567 |
| homeostatic | 9dpa | 62.55342244 | 140.6310273 | 101.5922248 | 1.168252968 |
| homeostatic | 9dpa | 110.3132756 | 155.2155312 | 132.7644034 | 0.490772075 |
| homeostatic | 9dpa | 118.1599179 | 161.2802914 | 139.7201047 | 0.444808619 |
| homeostatic | 9dpa | 47.93892667 | 37.26110296 | 42.60001482 | -0.377776069 |
| homeostatic | 9dpa | 2024.38114 | 1884.075896 | 1954.228518 | -0.103365057 |

| | | | | | |
|---|---|---|---|---|---|
| homeostatic | 9dpa | 46.23699677 | 12.21881515 | 29.22790596 | -1.918208344 |
| homeostatic | 9dpa | 48.19046443 | 22.78540787 | 35.48793615 | -1.075737494 |
| homeostatic | 9dpa | 5780.610967 | 4641.065156 | 5210.838062 | -0.316946608 |
| homeostatic | 9dpa | 708.5900266 | 863.3539368 | 785.9719817 | 0.284542108 |
| homeostatic | 9dpa | 96.66193182 | 18.52805825 | 57.59499503 | -2.38382867 |
| homeostatic | 9dpa | 25.47184517 | 55.49867256 | 40.48525886 | 1.125368353 |
| homeostatic | 9dpa | 74.78980942 | 65.16576945 | 69.97778943 | -0.194951247 |
| homeostatic | 9dpa | 33.30898988 | 9.47354445 | 21.39126716 | -1.824397954 |
| homeostatic | 9dpa | 200.6399945 | 258.0054564 | 229.3227254 | 0.3612064 |
| homeostatic | 9dpa | 196.1198289 | 215.2074984 | 205.6636637 | 0.134378715 |
| homeostatic | 9dpa | 200.2731778 | 170.7237974 | 185.4984876 | -0.234231067 |
| homeostatic | 9dpa | 74.27320634 | 20.57147195 | 47.42233915 | -1.851709333 |
| homeostatic | 9dpa | 47.79183697 | 70.51102094 | 59.15142895 | 0.565040738 |
| homeostatic | 9dpa | 75.91849546 | 53.14866776 | 64.53358161 | -0.514312748 |
| homeostatic | 9dpa | 78.09656355 | 59.14750206 | 68.62203281 | -0.409833415 |
| homeostatic | 9dpa | 123.1979608 | 105.3086635 | 114.2533122 | -0.233439985 |
| homeostatic | 9dpa | 55.1488387 | 79.98618419 | 67.56751144 | 0.536090728 |
| homeostatic | 9dpa | 951.0472894 | 1450.620009 | 1200.833649 | 0.609277242 |
| homeostatic | 9dpa | 11.88765493 | 43.08083147 | 27.4842432 | 1.859468173 |
| homeostatic | 9dpa | 355.8472146 | 393.7664784 | 374.8068465 | 0.148613755 |
| homeostatic | 9dpa | 130.5150434 | 141.5994299 | 136.0572366 | 0.11638244 |
| homeostatic | 9dpa | 47.76704919 | 57.75367603 | 52.76036261 | 0.276593645 |
| homeostatic | 9dpa | 135.3797956 | 184.2471325 | 159.813464 | 0.442531749 |
| homeostatic | 9dpa | 14.1856489 | 51.64596483 | 32.91580687 | 1.863224933 |
| homeostatic | 9dpa | 31.88226888 | 14.83567435 | 23.35897162 | -1.109803597 |
| homeostatic | 9dpa | 267.5649862 | 129.0461796 | 198.3055829 | -1.051807993 |
| homeostatic | 9dpa | 22.53871182 | 32.89678472 | 27.71774827 | 0.540316531 |
| homeostatic | 9dpa | 65.34527428 | 38.1736358 | 51.75945504 | -0.780071013 |
| homeostatic | 9dpa | 1064.460753 | 1339.457721 | 1201.959237 | 0.330838994 |
| homeostatic | 9dpa | 102.5312995 | 37.64219281 | 70.08674617 | -1.445507732 |
| homeostatic | 9dpa | 74.25258395 | 214.0916104 | 144.1720972 | 1.527851192 |
| homeostatic | 9dpa | 74.52471108 | 38.47048901 | 56.49760005 | -0.951249178 |
| homeostatic | 9dpa | 32.58386481 | 18.83680768 | 25.71033624 | -0.782499998 |
| homeostatic | 9dpa | 409.2304318 | 376.7001792 | 392.9653055 | -0.123501775 |
| homeostatic | 9dpa | 35.74382714 | 7.012596844 | 21.37821199 | -2.340405672 |
| homeostatic | 9dpa | 23.83849864 | 88.26558047 | 56.05203955 | 1.887841642 |
| homeostatic | 9dpa | 47.53444758 | 39.37945948 | 43.45695353 | -0.275896712 |
| homeostatic | 9dpa | 20.70536849 | 31.05373849 | 25.87955349 | 0.580903607 |
| homeostatic | 9dpa | 129.1559719 | 61.31196028 | 95.23396609 | -1.072006123 |
| homeostatic | 9dpa | 30.53769908 | 61.08714823 | 45.81242365 | 0.998514363 |
| homeostatic | 9dpa | 43.727123 | 58.30430092 | 51.01571196 | 0.416011587 |
| homeostatic | 9dpa | 93.85337918 | 11.91833011 | 52.88585465 | -2.98024789 |
| homeostatic | 9dpa | 1373.334453 | 1462.607413 | 1417.970933 | 0.090937894 |
| homeostatic | 9dpa | 29.49728219 | 18.79515739 | 24.14621979 | -0.653808067 |
| homeostatic | 9dpa | 3.117974954 | 24.96103143 | 14.03950319 | 3.000051278 |

| | | | | | |
|---|---|---|---|---|---|
| homeostatic | 9dpa | 104.2867679 | 117.8034228 | 111.0450954 | 0.164507322 |
| homeostatic | 9dpa | 96.71281756 | 26.24035039 | 61.47658398 | -1.884155897 |
| homeostatic | 9dpa | 92.02301537 | 56.18062666 | 74.10182101 | -0.711251532 |
| homeostatic | 9dpa | 816.258142 | 907.5220164 | 861.8900792 | 0.154455693 |
| homeostatic | 9dpa | 38.02578213 | 82.95711939 | 60.49145076 | 1.124959096 |
| homeostatic | 9dpa | 30.65595881 | 70.4287964 | 50.54237761 | 1.19810217 |
| homeostatic | 9dpa | 13045.28495 | 15635.09526 | 14340.1901 | 0.26125241 |
| homeostatic | 9dpa | 93.95549471 | 81.65378785 | 87.80464128 | -0.199341707 |
| homeostatic | 9dpa | 91.14177075 | 78.46270812 | 84.80223943 | -0.228768162 |
| homeostatic | 9dpa | 31.22989018 | 8.619802075 | 19.92484613 | -1.858617149 |
| homeostatic | 9dpa | 26.49673968 | 51.62713456 | 39.06193712 | 0.959371262 |
| homeostatic | 9dpa | 26.49673968 | 51.62713456 | 39.06193712 | 0.959371262 |
| homeostatic | 9dpa | 55.45564181 | 20.09868893 | 37.77716537 | -1.465976216 |
| homeostatic | 9dpa | 55.45564181 | 20.09868893 | 37.77716537 | -1.465976216 |
| homeostatic | 9dpa | 55.45564181 | 20.09868893 | 37.77716537 | -1.465976216 |
| homeostatic | 9dpa | 143.2537778 | 71.53658407 | 107.3951809 | -1.003567134 |
| homeostatic | 9dpa | 69.65139918 | 55.18264796 | 62.41702357 | -0.321928039 |
| homeostatic | 9dpa | 556.068697 | 484.7154079 | 520.3920525 | -0.198319262 |
| homeostatic | 9dpa | 8.624624859 | 44.46321293 | 26.54391889 | 2.367300878 |
| homeostatic | 9dpa | 188.3827092 | 171.7810308 | 180.08187 | -0.129780028 |
| homeostatic | 9dpa | 48.24935233 | 30.51964393 | 39.38449813 | -0.669319366 |
| homeostatic | 9dpa | 79.03723994 | 70.09775913 | 74.56749953 | -0.170667816 |
| homeostatic | 9dpa | 50.03592189 | 57.18385208 | 53.60988698 | 0.202582027 |
| homeostatic | 9dpa | 75.14144793 | 55.4141638 | 65.27780586 | -0.434873164 |
| homeostatic | 9dpa | 220.8163381 | 77.51981147 | 149.1680748 | -1.510594127 |
| homeostatic | 9dpa | 48.67009093 | 64.49143676 | 56.58076385 | 0.399209497 |
| homeostatic | 9dpa | 648.6505387 | 695.0370698 | 671.8438042 | 0.103129067 |
| homeostatic | 9dpa | 1542.870675 | 1341.422113 | 1442.146394 | -0.20177357 |
| homeostatic | 9dpa | 140.8378183 | 104.602542 | 122.7201802 | -0.432508168 |
| homeostatic | 9dpa | 93.27368177 | 102.7741837 | 98.02393273 | 0.138521859 |
| homeostatic | 9dpa | 2609.062445 | 2073.342596 | 2341.20252 | -0.331435568 |
| homeostatic | 9dpa | 30.5695681 | 24.79710274 | 27.68333542 | -0.292524002 |
| homeostatic | 9dpa | 112.5349602 | 145.9038917 | 129.2194259 | 0.370812816 |
| homeostatic | 9dpa | 31.40911647 | 45.82819737 | 38.61865692 | 0.552567128 |
| homeostatic | 9dpa | 39.71313562 | 77.40384792 | 58.55849177 | 0.964092305 |
| homeostatic | 9dpa | 39.71313562 | 77.40384792 | 58.55849177 | 0.964092305 |
| homeostatic | 9dpa | 62.03361813 | 42.09476735 | 52.06419274 | -0.558809098 |
| homeostatic | 9dpa | 24.15478582 | 3.005398648 | 13.58009223 | -2.993329332 |
| homeostatic | 9dpa | 87.63365593 | 44.15916138 | 65.89640865 | -0.988014055 |
| homeostatic | 9dpa | 37.86571653 | 32.40300224 | 35.13435938 | -0.236862084 |
| homeostatic | 9dpa | 51.95288497 | 34.59048028 | 43.27168263 | -0.588305614 |
| homeostatic | 9dpa | 34.74575893 | 42.24070101 | 38.49322997 | 0.272955554 |
| homeostatic | 9dpa | 80.81959729 | 57.85209117 | 69.33584423 | -0.470779373 |
| homeostatic | 9dpa | 31.95846222 | 4.007198197 | 17.98283021 | -2.985455083 |
| homeostatic | 9dpa | 1182.516286 | 1236.698485 | 1209.607385 | 0.062947033 |

| | | | | | |
|---|---|---|---|---|---|
| homeostatic | 9dpa | 45.0484217 | 37.12634833 | 41.08738502 | -0.28573715 |
| homeostatic | 9dpa | 361.3240986 | 396.2772094 | 378.800654 | 0.131519612 |
| homeostatic | 9dpa | 825.7691724 | 868.0976052 | 846.9333888 | 0.069701526 |
| homeostatic | 9dpa | 12.73173106 | 63.5720983 | 38.15191468 | 2.320065188 |
| homeostatic | 9dpa | 253.8656407 | 178.1206206 | 215.9931307 | -0.508326513 |
| homeostatic | 9dpa | 238.0327804 | 121.508702 | 179.7707412 | -0.968782737 |
| homeostatic | 9dpa | 50.96959151 | 20.37091407 | 35.67025279 | -1.320269503 |
| homeostatic | 9dpa | 86.80114128 | 73.17322424 | 79.98718276 | -0.253537641 |
| homeostatic | 9dpa | 9.963022829 | 34.74840223 | 22.35571253 | 1.80518024 |
| homeostatic | 9dpa | 198.8133423 | 239.3763738 | 219.094858 | 0.266757288 |
| homeostatic | 9dpa | 226.5703074 | 258.761999 | 242.6661532 | 0.187177316 |
| homeostatic | 9dpa | 94.69983764 | 86.07458522 | 90.38721143 | -0.145726678 |
| homeostatic | 9dpa | 30.1252778 | 41.61596917 | 35.87062348 | 0.468144913 |
| homeostatic | 9dpa | 37.37926423 | 49.01499414 | 43.19712919 | 0.392055901 |
| homeostatic | 9dpa | 46.15179005 | 39.30668389 | 42.72923697 | -0.242828238 |
| homeostatic | 9dpa | 9.24546617 | 45.5862448 | 27.41585549 | 2.298511215 |
| homeostatic | 9dpa | 15.99710845 | 30.72745873 | 23.36228359 | 0.942350019 |
| homeostatic | 9dpa | 15.99710845 | 30.72745873 | 23.36228359 | 0.942350019 |
| homeostatic | 9dpa | 15.99710845 | 30.72745873 | 23.36228359 | 0.942350019 |
| homeostatic | 9dpa | 15.99710845 | 30.72745873 | 23.36228359 | 0.942350019 |
| homeostatic | 9dpa | 49.14320638 | 40.50289851 | 44.82305244 | -0.276682653 |
| homeostatic | 9dpa | 8.902838564 | 69.77472136 | 39.33877996 | 2.971621119 |
| homeostatic | 9dpa | 8.902838564 | 69.77472136 | 39.33877996 | 2.971621119 |
| homeostatic | 9dpa | 5650.819315 | 5297.591605 | 5474.20546 | -0.093327227 |
| homeostatic | 9dpa | 5.269352212 | 26.81866009 | 16.04400615 | 2.351417219 |
| homeostatic | 9dpa | 11.84739441 | 21.98610868 | 16.91675154 | 0.89782018 |
| homeostatic | 9dpa | 4131.95078 | 4388.87773 | 4260.414255 | 0.086854795 |
| homeostatic | 9dpa | 64.23903378 | 51.88590664 | 58.06247021 | -0.296561618 |
| homeostatic | 9dpa | 61.82117787 | 72.18187891 | 67.00152839 | 0.21451041 |
| homeostatic | 9dpa | 29.22782747 | 55.16286151 | 42.19534449 | 0.914049099 |
| homeostatic | 9dpa | 83.27597316 | 118.9593239 | 101.1176485 | 0.515047848 |
| homeostatic | 9dpa | 175.5653246 | 129.491616 | 152.5284703 | -0.443008204 |
| homeostatic | 9dpa | 137.2527327 | 173.3587558 | 155.3057443 | 0.338503289 |
| homeostatic | 9dpa | 78.69899214 | 69.37889558 | 74.03894386 | -0.178316203 |
| homeostatic | 9dpa | 518.6497494 | 458.0374534 | 488.3436014 | -0.17862009 |
| homeostatic | 9dpa | 43.80688862 | 70.09629296 | 56.95159079 | 0.675577805 |
| homeostatic | 9dpa | 349.567474 | 378.2705035 | 363.9189887 | 0.119565309 |
| homeostatic | 9dpa | 14.24750715 | 37.88285148 | 26.06517932 | 1.410565222 |
| homeostatic | 9dpa | 50.46860083 | 27.16145175 | 38.81502629 | -0.887826085 |
| homeostatic | 9dpa | 43.03531033 | 17.25179995 | 30.14355514 | -1.315463637 |
| homeostatic | 9dpa | 217.9221832 | 181.1949664 | 199.5585748 | -0.266883687 |
| homeostatic | 9dpa | 31.04547793 | 6.177763887 | 18.61162091 | -2.318318195 |
| homeostatic | 9dpa | 111.3897048 | 55.14355276 | 83.2666288 | -1.014407968 |
| homeostatic | 9dpa | 30.15627422 | 20.04069636 | 25.09848529 | -0.577690679 |
| homeostatic | 9dpa | 20.47822283 | 5.446567741 | 12.96239528 | -1.917420471 |

| | | | | | |
|---|---|---|---|---|---|
| homeostatic | 9dpa | 111.7428741 | 133.0592936 | 122.4010839 | 0.25116506 |
| homeostatic | 9dpa | 51.11029701 | 61.63484894 | 56.37257298 | 0.265378242 |
| homeostatic | 9dpa | 3371.649374 | 3651.978714 | 3511.814044 | 0.11528738 |
| homeostatic | 9dpa | 43.66739294 | 32.95250761 | 38.30995028 | -0.404046389 |
| homeostatic | 9dpa | 47.94295366 | 92.14057029 | 70.04176198 | 0.943629351 |
| homeostatic | 9dpa | 90.2423844 | 99.75587599 | 94.9991302 | 0.155730422 |
| homeostatic | 9dpa | 52.33232624 | 25.86482281 | 39.09857453 | -1.017173401 |
| homeostatic | 9dpa | 31.39597114 | 20.57189635 | 25.98393374 | -0.625706493 |
| homeostatic | 9dpa | 1136.529785 | 1078.501419 | 1107.515602 | -0.075857457 |
| homeostatic | 9dpa | 39.72267702 | 8.014396394 | 23.86853671 | -2.300738621 |
| homeostatic | 9dpa | 4312.186164 | 3864.434363 | 4088.310263 | -0.158491901 |
| homeostatic | 9dpa | 30.06039951 | 19.13853496 | 24.59946723 | -0.658232226 |
| homeostatic | 9dpa | 26.8019473 | 40.76914297 | 33.78554513 | 0.601553005 |
| homeostatic | 9dpa | 265.9916299 | 235.2471312 | 250.6193805 | -0.179719074 |
| homeostatic | 9dpa | 41.24290928 | 33.42418591 | 37.33354759 | -0.30494084 |
| homeostatic | 9dpa | 139.1474177 | 108.6856614 | 123.9165395 | -0.358043854 |
| homeostatic | 9dpa | 63.20936995 | 32.66812891 | 47.93874943 | -0.952610215 |
| homeostatic | 9dpa | 256.1403407 | 285.3886521 | 270.7644964 | 0.160413667 |
| homeostatic | 9dpa | 28.48568825 | 40.98796142 | 34.73682484 | 0.52170737 |
| homeostatic | 9dpa | 938.0825512 | 746.0751135 | 842.0788323 | -0.330696081 |
| homeostatic | 9dpa | 313.5733073 | 288.0502918 | 300.8117996 | -0.121431771 |
| homeostatic | 9dpa | 2367.90712 | 2503.439778 | 2435.673449 | 0.080701923 |
| homeostatic | 9dpa | 29.07566903 | 23.66009039 | 26.36787971 | -0.304142088 |
| homeostatic | 9dpa | 60.73666079 | 48.56336479 | 54.65001279 | -0.319524088 |
| homeostatic | 9dpa | 69.46545777 | 106.4402412 | 87.95284949 | 0.615274783 |
| homeostatic | 9dpa | 168.0181229 | 207.5790139 | 187.7985684 | 0.305574642 |
| homeostatic | 9dpa | 80.74321009 | 29.53491289 | 55.13906149 | -1.449128436 |
| homeostatic | 9dpa | 480.0702269 | 587.2531014 | 533.6616641 | 0.290903209 |
| homeostatic | 9dpa | 67.16053492 | 47.31835558 | 57.23944525 | -0.509379835 |
| homeostatic | 9dpa | 28.45650682 | 57.05572728 | 42.75611705 | 1.005950985 |
| homeostatic | 9dpa | 72.15242329 | 64.08190326 | 68.11716328 | -0.161968644 |
| homeostatic | 9dpa | 95.07577129 | 84.01306316 | 89.54441723 | -0.165752516 |
| homeostatic | 9dpa | 212.4448973 | 127.8746079 | 170.1597526 | -0.732120089 |
| homeostatic | 9dpa | 58.67229994 | 10.85282845 | 34.76256419 | -2.428671452 |
| homeostatic | 9dpa | 183.6734404 | 150.7045724 | 167.1890064 | -0.285742287 |
| homeostatic | 9dpa | 316.423459 | 158.9714011 | 237.69743 | -0.992632636 |
| homeostatic | 9dpa | 20.6528015 | 42.16748591 | 31.41014371 | 1.024966455 |
| homeostatic | 9dpa | 65.19382273 | 91.39124644 | 78.29253458 | 0.482918094 |
| homeostatic | 9dpa | 749.7312674 | 690.7075993 | 720.2194333 | -0.119315789 |
| homeostatic | 9dpa | 11.84170756 | 25.79300052 | 18.81735404 | 1.12227707 |
| homeostatic | 9dpa | 17.57795627 | 27.54353196 | 22.56074412 | 0.645875778 |
| homeostatic | 9dpa | 94.16242957 | 84.23610686 | 89.19926822 | -0.159778943 |
| homeostatic | 9dpa | 42.50235256 | 33.99999101 | 38.25117178 | -0.309635283 |
| homeostatic | 9dpa | 10.82396039 | 52.81806395 | 31.82101217 | 2.284206966 |
| homeostatic | 9dpa | 302.6490939 | 318.9714182 | 310.8102561 | 0.073912656 |

| | | | | | |
|---|---|---|---|---|---|
| homeostatic | 9dpa | 12.83877182 | 30.59670207 | 21.71773694 | 1.25187653 |
| homeostatic | 9dpa | 315.9733178 | 182.939385 | 249.4563514 | -0.790007524 |
| homeostatic | 9dpa | 34.10776888 | 43.83908029 | 38.97342459 | 0.360012134 |
| homeostatic | 9dpa | 24.02371973 | 49.53692756 | 36.78032365 | 1.038676151 |
| homeostatic | 9dpa | 4153.864757 | 3743.116332 | 3948.490544 | -0.149803355 |
| homeostatic | 9dpa | 765.0987555 | 624.6500121 | 694.8743838 | -0.291749704 |
| homeostatic | 9dpa | 37.13711599 | 50.69547101 | 43.9162935 | 0.454715105 |
| homeostatic | 9dpa | 24.70480937 | 6.860706524 | 15.78275795 | -1.84977458 |
| homeostatic | 9dpa | 38.17865034 | 75.66022668 | 56.91943851 | 0.988066938 |
| homeostatic | 9dpa | 131.5279321 | 118.9538045 | 125.2408683 | -0.150375667 |
| homeostatic | 9dpa | 44.4834198 | 5.676864112 | 25.08014196 | -2.96301125 |
| homeostatic | 9dpa | 26.11737012 | 38.88184173 | 32.49960592 | 0.574312313 |
| homeostatic | 9dpa | 50.28878399 | 66.11776457 | 58.20327428 | 0.393051363 |
| homeostatic | 9dpa | 52.04819786 | 40.37840304 | 46.21330045 | -0.365485564 |
| homeostatic | 9dpa | 629.2815401 | 500.6867565 | 564.9841483 | -0.33158346 |
| homeostatic | 9dpa | 126.4023665 | 85.71537756 | 106.058872 | -0.557731917 |
| homeostatic | 9dpa | 30.07366654 | 37.3943754 | 33.73402097 | 0.310279322 |
| homeostatic | 9dpa | 197.3010433 | 157.5536871 | 177.4273652 | -0.326102683 |
| homeostatic | 9dpa | 111.2179362 | 125.3655625 | 118.2917494 | 0.168984569 |
| homeostatic | 9dpa | 26.90576661 | 9.938116627 | 18.42194162 | -1.433307443 |
| homeostatic | 9dpa | 45.55245585 | 17.69895365 | 31.62570475 | -1.357047468 |
| homeostatic | 9dpa | 22.7715163 | 57.34822028 | 40.05986829 | 1.330699146 |
| homeostatic | 9dpa | 5793.818946 | 5371.754345 | 5582.786645 | -0.108757325 |
| homeostatic | 9dpa | 13240.68578 | 11754.66424 | 12497.67501 | -0.171707585 |
| homeostatic | 9dpa | 48.4003524 | 96.84758859 | 72.6239705 | 1.000050617 |
| homeostatic | 9dpa | 309.7036541 | 342.7651757 | 326.2344149 | 0.151214666 |
| homeostatic | 9dpa | 479.8536296 | 402.903476 | 441.3785528 | -0.253107676 |
| homeostatic | 9dpa | 106.4110906 | 121.9356902 | 114.1733904 | 0.198274275 |
| homeostatic | 9dpa | 112.4974058 | 129.8240428 | 121.1607243 | 0.20981915 |
| homeostatic | 9dpa | 39.07220672 | 11.17615762 | 25.12418217 | -1.803251694 |
| homeostatic | 9dpa | 146.0722703 | 127.3481813 | 136.7102258 | -0.193401106 |
| homeostatic | 9dpa | 42.10247806 | 33.54162291 | 37.82205049 | -0.328484252 |
| homeostatic | 9dpa | 100.2956457 | 38.34354849 | 69.31959711 | -1.386796799 |
| homeostatic | 9dpa | 52.90666908 | 14.70151398 | 33.80409153 | -1.847933896 |
| homeostatic | 9dpa | 768.3398503 | 615.2389598 | 691.789405 | -0.321943256 |
| homeostatic | 9dpa | 326.2850355 | 295.2051464 | 310.7450909 | -0.148876831 |
| homeostatic | 9dpa | 76.42081317 | 9.8510289 | 43.13592103 | -2.95154736 |
| homeostatic | 9dpa | 46.63681298 | 31.98128863 | 39.30905081 | -0.534189958 |
| homeostatic | 9dpa | 33.19313238 | 25.07161496 | 29.13237367 | -0.397637955 |
| homeostatic | 9dpa | 5413.214841 | 2867.07366 | 4140.14425 | -0.916953879 |
| homeostatic | 9dpa | 54.39982577 | 64.54142805 | 59.47062691 | 0.239519131 |
| homeostatic | 9dpa | 75.57484776 | 64.06666673 | 69.82075725 | -0.237815887 |
| homeostatic | 9dpa | 21.35921995 | 2.750383873 | 12.05480191 | -2.971009503 |
| homeostatic | 9dpa | 124.4371738 | 153.278112 | 138.8576429 | 0.303167665 |
| homeostatic | 9dpa | 116.5424028 | 39.82007754 | 78.18124015 | -1.549775154 |

| | | | | | |
|---|---|---|---|---|---|
| homeostatic | 9dpa | 578.186063 | 510.0341657 | 544.1101144 | -0.181841862 |
| homeostatic | 9dpa | 71.2755659 | 93.04205766 | 82.15881178 | 0.377987853 |
| homeostatic | 9dpa | 5527.166401 | 6284.539427 | 5905.852914 | 0.185322394 |
| homeostatic | 9dpa | 466.8790955 | 561.8874246 | 514.3832601 | 0.268137122 |
| homeostatic | 9dpa | 37.81944748 | 4.842031154 | 21.33073932 | -2.957195186 |
| homeostatic | 9dpa | 1290.366577 | 1358.400003 | 1324.38329 | 0.074314417 |
| homeostatic | 9dpa | 127.5734503 | 107.1220196 | 117.3477349 | -0.259771244 |
| homeostatic | 9dpa | 153.3277242 | 134.0565603 | 143.6921422 | -0.199156109 |
| homeostatic | 9dpa | 28.76434869 | 5.477945974 | 17.12114733 | -2.387722432 |
| homeostatic | 9dpa | 36.72135534 | 68.51183183 | 52.61659359 | 0.899971756 |
| homeostatic | 9dpa | 3.637637447 | 21.46431741 | 12.55097743 | 2.562011115 |
| homeostatic | 9dpa | 44.1192789 | 8.68226276 | 26.40077083 | -2.337487563 |
| homeostatic | 9dpa | 267.6214075 | 292.9954022 | 280.3084048 | 0.132436342 |
| homeostatic | 9dpa | 1173.147553 | 1363.998811 | 1268.573182 | 0.218067171 |
| homeostatic | 9dpa | 46.5420505 | 62.22174117 | 54.38189583 | 0.419801599 |
| homeostatic | 9dpa | 271.4332036 | 310.7655427 | 291.0993731 | 0.195120106 |
| homeostatic | 9dpa | 30.90211239 | 23.60407566 | 27.25309402 | -0.400750427 |
| homeostatic | 9dpa | 14.14405067 | 69.96544839 | 42.05474953 | 2.307681077 |
| homeostatic | 9dpa | 38.92321869 | 48.29989498 | 43.61155683 | 0.295767895 |
| homeostatic | 9dpa | 418.6923525 | 353.6667195 | 386.179536 | -0.24199977 |
| homeostatic | 9dpa | 49.07172177 | 41.80092984 | 45.43632581 | -0.230001207 |
| homeostatic | 9dpa | 235.5650766 | 262.9901748 | 249.2776257 | 0.158682216 |
| homeostatic | 9dpa | 415.9922623 | 365.7434529 | 390.8678576 | -0.183752502 |
| homeostatic | 9dpa | 24.35749333 | 47.36701779 | 35.86225556 | 0.956730329 |
| homeostatic | 9dpa | 132.8696004 | 199.8212022 | 166.3454013 | 0.587517542 |
| homeostatic | 9dpa | 171.9322591 | 148.6769371 | 160.3045981 | -0.206996401 |
| homeostatic | 9dpa | 1524.166255 | 1447.003205 | 1485.58473 | -0.074587822 |
| homeostatic | 9dpa | 28.2922286 | 23.62419507 | 25.95821184 | -0.255658791 |
| homeostatic | 9dpa | 54.00720013 | 43.45054777 | 48.72887395 | -0.311558157 |
| homeostatic | 9dpa | 93.99209879 | 85.40237605 | 89.69723742 | -0.144941822 |
| homeostatic | 9dpa | 77.32238564 | 64.70472177 | 71.0135537 | -0.253550796 |
| homeostatic | 9dpa | 1282.315772 | 1163.662804 | 1222.989288 | -0.14053587 |
| homeostatic | 9dpa | 1706.851187 | 1549.385798 | 1628.118492 | -0.139113054 |
| homeostatic | 9dpa | 54.45902445 | 44.10071883 | 49.27987164 | -0.290543491 |
| homeostatic | 9dpa | 282.3662437 | 314.2542845 | 298.3102641 | 0.155070623 |
| homeostatic | 9dpa | 282.3662437 | 314.2542845 | 298.3102641 | 0.155070623 |
| homeostatic | 9dpa | 81.82815699 | 54.90227468 | 68.36521584 | -0.568952455 |
| homeostatic | 9dpa | 185.630755 | 164.1729517 | 174.9018534 | -0.170760428 |
| homeostatic | 9dpa | 35.3112992 | 4.568562308 | 19.93993075 | -2.952259167 |
| homeostatic | 9dpa | 2945.772542 | 3088.752202 | 3017.262372 | 0.068217481 |
| homeostatic | 9dpa | 83.07622852 | 67.35885672 | 75.21754262 | -0.298603203 |
| homeostatic | 9dpa | 33.95826018 | 77.69749991 | 55.82788004 | 1.193623193 |
| homeostatic | 9dpa | 140.8707306 | 161.4419913 | 151.156361 | 0.198154704 |
| homeostatic | 9dpa | 510.3888328 | 347.3387323 | 428.8637826 | -0.554221708 |
| homeostatic | 9dpa | 55.29947935 | 39.22782392 | 47.26365163 | -0.495603468 |

| | | | | | |
|---|---|---|---|---|---|
| homeostatic | 9dpa | 185.1062181 | 199.0228708 | 192.0645445 | 0.107945669 |
| homeostatic | 9dpa | 537.096614 | 499.4876308 | 518.2921224 | -0.10138154 |
| homeostatic | 9dpa | 193.3827174 | 161.953364 | 177.6680407 | -0.25591406 |
| homeostatic | 9dpa | 109.8391604 | 71.93926758 | 90.88921401 | -0.61113842 |
| homeostatic | 9dpa | 83.42969296 | 141.0672405 | 112.2484667 | 0.756288885 |
| homeostatic | 9dpa | 271.7518392 | 194.7426885 | 233.2472639 | -0.479243736 |
| homeostatic | 9dpa | 54.04784262 | 15.19156445 | 34.61970353 | -1.831772843 |
| homeostatic | 9dpa | 606.6515205 | 734.3968301 | 670.5241753 | 0.275977585 |
| homeostatic | 9dpa | 397.662247 | 252.7590874 | 325.2106672 | -0.655646847 |
| homeostatic | 9dpa | 36.11207311 | 7.346530027 | 21.72930157 | -2.288082311 |
| homeostatic | 9dpa | 319.9442276 | 271.1775226 | 295.5608751 | -0.236340192 |
| homeostatic | 9dpa | 200.2298611 | 222.1505121 | 211.1901866 | 0.144025301 |
| homeostatic | 9dpa | 550.1942478 | 404.3138227 | 477.2540353 | -0.443691149 |
| homeostatic | 9dpa | 30.5445124 | 62.21671755 | 46.38061497 | 1.028177054 |
| homeostatic | 9dpa | 31.93738848 | 16.78110619 | 24.35924734 | -0.927867936 |
| homeostatic | 9dpa | 118.4489512 | 42.64066298 | 80.54480709 | -1.47334264 |
| homeostatic | 9dpa | 45.52747761 | 17.89562579 | 31.7115517 | -1.347816494 |
| homeostatic | 9dpa | 1174.018418 | 1245.951049 | 1209.984733 | 0.088563832 |
| homeostatic | 9dpa | 124.5205042 | 79.13460679 | 101.8275555 | -0.654915342 |
| homeostatic | 9dpa | 120.4265611 | 102.074356 | 111.2504585 | -0.232192636 |
| homeostatic | 9dpa | 12.40245462 | 94.76188818 | 53.5821714 | 2.93190694 |
| homeostatic | 9dpa | 315.6276801 | 214.3150961 | 264.9713881 | -0.559815641 |
| homeostatic | 9dpa | 60.05961722 | 42.83232713 | 51.44597217 | -0.482215197 |
| homeostatic | 9dpa | 6.101355193 | 46.85908089 | 26.48021804 | 2.943322857 |
| homeostatic | 9dpa | 6.101355193 | 46.85908089 | 26.48021804 | 2.943322857 |
| homeostatic | 9dpa | 108.7050009 | 130.5519425 | 119.6284717 | 0.261099377 |
| homeostatic | 9dpa | 62.42812511 | 51.37856132 | 56.90334321 | -0.267765721 |
| homeostatic | 9dpa | 83.9464654 | 72.99230665 | 78.46938603 | -0.203102951 |
| homeostatic | 9dpa | 30.77436141 | 62.39440272 | 46.58438207 | 1.016460248 |
| homeostatic | 9dpa | 25.79356533 | 73.17700338 | 49.48528435 | 1.501994185 |
| homeostatic | 9dpa | 43.2788186 | 35.97823744 | 39.62852802 | -0.251525729 |
| homeostatic | 9dpa | 73.54210837 | 54.5673864 | 64.05474739 | -0.43220719 |
| homeostatic | 9dpa | 9.431125873 | 26.8454491 | 18.13828749 | 1.514019836 |
| homeostatic | 9dpa | 63.19337459 | 41.95899029 | 52.57618244 | -0.585781708 |
| homeostatic | 9dpa | 268.3407623 | 251.103572 | 259.7221671 | -0.097132347 |
| homeostatic | 9dpa | 607.5471391 | 575.3085467 | 591.4278429 | -0.078756155 |
| homeostatic | 9dpa | 45.05420881 | 31.05374967 | 38.05397924 | -0.529195151 |
| homeostatic | 9dpa | 48.74023349 | 65.5920219 | 57.16612769 | 0.429429851 |
| homeostatic | 9dpa | 32.54889545 | 89.88516194 | 61.21702869 | 1.464642856 |
| homeostatic | 9dpa | 113.8750954 | 101.7292521 | 107.8021738 | -0.158236922 |
| homeostatic | 9dpa | 796.8128578 | 840.8464152 | 818.8296365 | 0.080658806 |
| homeostatic | 9dpa | 194.0197779 | 144.5607198 | 169.2902488 | -0.426761437 |
| homeostatic | 9dpa | 118.7980916 | 147.8290121 | 133.3135518 | 0.317037041 |
| homeostatic | 9dpa | 171.6316309 | 211.7182795 | 191.6749552 | 0.29994181 |
| homeostatic | 9dpa | 20.34756055 | 41.44311552 | 30.89533804 | 1.023358812 |

| | | | | | |
|---|---|---|---|---|---|
| homeostatic | 9dpa | 53.00139895 | 32.41957297 | 42.71048596 | -0.702383009 |
| homeostatic | 9dpa | 454.6289084 | 343.8552629 | 399.2420857 | -0.402911997 |
| homeostatic | 9dpa | 53.47073973 | 72.2925501 | 62.88164491 | 0.43621019 |
| homeostatic | 9dpa | 326.0713115 | 306.0105013 | 316.0409064 | -0.094962505 |
| homeostatic | 9dpa | 50.65070823 | 42.34763978 | 46.49917401 | -0.25838102 |
| homeostatic | 9dpa | 1227.169319 | 1130.47378 | 1178.82155 | -0.11636631 |
| homeostatic | 9dpa | 522.6767274 | 449.8478935 | 486.2623104 | -0.215192563 |
| homeostatic | 9dpa | 27.98650579 | 5.500767745 | 16.74363677 | -2.357285576 |
| homeostatic | 9dpa | 17.25107741 | 44.88373613 | 31.06740677 | 1.375875938 |
| homeostatic | 9dpa | 38.44036315 | 48.99052286 | 43.715443 | 0.336220401 |
| homeostatic | 9dpa | 99.50053705 | 13.02339414 | 56.26196559 | -2.930509272 |
| homeostatic | 9dpa | 151.7364469 | 207.6386683 | 179.6875576 | 0.450136724 |
| homeostatic | 9dpa | 64.44374632 | 34.76203609 | 49.60289121 | -0.886464231 |
| homeostatic | 9dpa | 285.8760212 | 254.2631831 | 270.0696022 | -0.169695045 |
| homeostatic | 9dpa | 259.2962953 | 278.757059 | 269.0266772 | 0.104425562 |
| homeostatic | 9dpa | 87.88160642 | 44.42733201 | 66.15446921 | -0.97994205 |
| homeostatic | 9dpa | 1175.276335 | 1110.876631 | 1143.076483 | -0.079467586 |
| homeostatic | 9dpa | 31.32407595 | 40.22730755 | 35.77569175 | 0.372627115 |
| homeostatic | 9dpa | 226.6135451 | 271.0312227 | 248.8223839 | 0.255211579 |
| homeostatic | 9dpa | 40.59051827 | 49.80255682 | 45.19653754 | 0.286233746 |
| homeostatic | 9dpa | 297.2816762 | 321.4887752 | 309.3852257 | 0.119216864 |
| homeostatic | 9dpa | 98.37187634 | 76.16412347 | 87.2679999 | -0.369727761 |
| homeostatic | 9dpa | 235.4683304 | 522.8630729 | 379.1657016 | 1.150855666 |
| homeostatic | 9dpa | 13.52995049 | 65.96131332 | 39.74563191 | 2.28284107 |
| homeostatic | 9dpa | 52.98197644 | 140.6440097 | 96.81299307 | 1.40874595 |
| homeostatic | 9dpa | 136.743117 | 163.3278343 | 150.0354757 | 0.256183696 |
| homeostatic | 9dpa | 77.89833316 | 68.30047259 | 73.09940288 | -0.197551115 |
| homeostatic | 9dpa | 400.1118065 | 337.0597588 | 368.5857826 | -0.249608266 |
| homeostatic | 9dpa | 108.6506349 | 148.5754628 | 128.6130488 | 0.450583199 |
| homeostatic | 9dpa | 570.2259989 | 469.1789524 | 519.7024756 | -0.281120113 |
| homeostatic | 9dpa | 570.2259989 | 469.1789524 | 519.7024756 | -0.281120113 |
| homeostatic | 9dpa | 570.2259989 | 469.1789524 | 519.7024756 | -0.281120113 |
| homeostatic | 9dpa | 570.2259989 | 469.1789524 | 519.7024756 | -0.281120113 |
| homeostatic | 9dpa | 82.93271905 | 30.28499568 | 56.60885736 | -1.450344523 |
| homeostatic | 9dpa | 600.3073054 | 654.5911933 | 627.4492494 | 0.125718132 |
| homeostatic | 9dpa | 5.269352212 | 40.24293747 | 22.75614484 | 2.935168758 |
| homeostatic | 9dpa | 14.03088729 | 68.53786224 | 41.28437477 | 2.288377204 |
| homeostatic | 9dpa | 153.3989383 | 179.6001864 | 166.4995624 | 0.229399091 |
| homeostatic | 9dpa | 260.3827931 | 296.6238203 | 278.5033067 | 0.190537942 |
| homeostatic | 9dpa | 26.04849827 | 5.076180342 | 15.56233931 | -2.361199282 |
| homeostatic | 9dpa | 47.57115669 | 41.46544234 | 44.51829952 | -0.20884828 |
| homeostatic | 9dpa | 101.3010031 | 27.72992881 | 64.51546594 | -1.869037576 |
| homeostatic | 9dpa | 420.9549391 | 446.0210507 | 433.4879949 | 0.080340632 |
| homeostatic | 9dpa | 1823.915195 | 1989.133829 | 1906.524512 | 0.125860392 |
| homeostatic | 9dpa | 120.1984771 | 131.7671429 | 125.98281 | 0.137813963 |

| | | | | | |
|---|---|---|---|---|---|
| homeostatic | 9dpa | 4326.969643 | 4785.31838 | 4556.144012 | 0.145010719 |
| homeostatic | 9dpa | 68.31496678 | 91.6014933 | 79.95823004 | 0.418074617 |
| homeostatic | 9dpa | 934.1583936 | 874.1187971 | 904.1385954 | -0.098935913 |
| homeostatic | 9dpa | 60.26122146 | 12.35552777 | 36.30837462 | -2.280615137 |
| homeostatic | 9dpa | 1363.729882 | 1221.174546 | 1292.452214 | -0.160261859 |
| homeostatic | 9dpa | 619.1926352 | 582.3834162 | 600.7880257 | -0.092712018 |
| homeostatic | 9dpa | 9.696464519 | 73.71801113 | 41.70723782 | 2.923991619 |
| homeostatic | 9dpa | 9.737479679 | 46.91958767 | 28.32853367 | 2.270591408 |
| homeostatic | 9dpa | 691.5082512 | 580.0555349 | 635.7818931 | -0.251550229 |
| homeostatic | 9dpa | 136.0330532 | 103.7463085 | 119.8896809 | -0.387359358 |
| homeostatic | 9dpa | 63.06804287 | 91.34743376 | 77.20773832 | 0.533492664 |
| homeostatic | 9dpa | 371.1565663 | 446.8188032 | 408.9876847 | 0.268964408 |
| homeostatic | 9dpa | 44.80289294 | 32.21556768 | 38.50923031 | -0.475437582 |
| homeostatic | 9dpa | 29.55401783 | 57.31345323 | 43.43373553 | 0.957426312 |
| homeostatic | 9dpa | 31.35009924 | 19.89971276 | 25.624906 | -0.638951116 |
| homeostatic | 9dpa | 42.47933972 | 11.9871731 | 27.23325641 | -1.821923385 |
| homeostatic | 9dpa | 48.31221518 | 34.37619757 | 41.34420637 | -0.495536388 |
| homeostatic | 9dpa | 156.1265079 | 187.2726559 | 171.6995819 | 0.268198375 |
| homeostatic | 9dpa | 83.47935225 | 40.88008576 | 62.179719 | -1.024155446 |
| homeostatic | 9dpa | 23.63333124 | 62.99898655 | 43.3161589 | 1.414815855 |
| homeostatic | 9dpa | 28.68360826 | 54.73149559 | 41.70755193 | 0.931439038 |
| homeostatic | 9dpa | 59.24212724 | 68.23377265 | 63.73794995 | 0.204780551 |
| homeostatic | 9dpa | 15.84970602 | 79.64973581 | 47.74972091 | 2.328721668 |
| homeostatic | 9dpa | 36.44019513 | 43.94185195 | 40.19102354 | 0.268972439 |
| homeostatic | 9dpa | 144.3665457 | 69.80022503 | 107.0833854 | -1.047085015 |
| homeostatic | 9dpa | 147.6659085 | 227.8140334 | 187.7399709 | 0.626494031 |
| homeostatic | 9dpa | 68.21741098 | 57.04452706 | 62.63096902 | -0.264709362 |
| homeostatic | 9dpa | 536.6323413 | 589.4753043 | 563.0538228 | 0.138153249 |
| homeostatic | 9dpa | 214.3480412 | 248.1530288 | 231.250535 | 0.208895963 |
| homeostatic | 9dpa | 29.00681627 | 5.843830704 | 17.42532348 | -2.300050385 |
| homeostatic | 9dpa | 29.09407251 | 23.48715525 | 26.29061388 | -0.317682684 |
| homeostatic | 9dpa | 231.8251028 | 200.6674466 | 216.2462747 | -0.207334623 |
| homeostatic | 9dpa | 37.47248509 | 49.84457756 | 43.65853132 | 0.399426022 |
| homeostatic | 9dpa | 132.302329 | 114.9191867 | 123.6107579 | -0.207552964 |
| homeostatic | 9dpa | 92.38698712 | 18.02044021 | 55.20371367 | -2.358662121 |
| homeostatic | 9dpa | 1181.712505 | 1091.880442 | 1136.796473 | -0.112123429 |
| homeostatic | 9dpa | 316.8757357 | 340.9918864 | 328.933811 | 0.109923632 |
| homeostatic | 9dpa | 196.4814504 | 131.2372115 | 163.8593309 | -0.580678559 |
| homeostatic | 9dpa | 584.9526594 | 509.0306925 | 546.9916759 | -0.201451307 |
| homeostatic | 9dpa | 40.224453 | 29.72239511 | 34.97342405 | -0.438578902 |
| homeostatic | 9dpa | 32.10243864 | 20.66618185 | 26.38431024 | -0.639544427 |
| homeostatic | 9dpa | 52.10097674 | 27.29457811 | 39.69777742 | -0.937125954 |
| homeostatic | 9dpa | 45.31806552 | 57.55740835 | 51.43773694 | 0.339327521 |
| homeostatic | 9dpa | 151.8022034 | 138.8082046 | 145.305204 | -0.129670654 |
| homeostatic | 9dpa | 129.2774991 | 174.3235864 | 151.8005427 | 0.433751013 |

| | | | | | |
|---|---|---|---|---|---|
| homeostatic | 9dpa | 97.67779796 | 47.264476 | 72.47113698 | -1.045468789 |
| homeostatic | 9dpa | 18.17258085 | 64.64983983 | 41.41121034 | 1.829120557 |
| homeostatic | 9dpa | 152.9997176 | 114.8428537 | 133.9212856 | -0.408066512 |
| homeostatic | 9dpa | 176.6751235 | 140.8109324 | 158.743028 | -0.327133453 |
| homeostatic | 9dpa | 380.1009245 | 297.4080134 | 338.754469 | -0.355090875 |
| homeostatic | 9dpa | 15.29296 | 40.234597 | 27.7637785 | 1.398956484 |
| homeostatic | 9dpa | 245.0117516 | 216.9085388 | 230.9601452 | -0.170870317 |
| homeostatic | 9dpa | 126.597562 | 109.0323228 | 117.8149424 | -0.218798686 |
| homeostatic | 9dpa | 29.95513129 | 24.84153287 | 27.39833208 | -0.270459165 |
| homeostatic | 9dpa | 41.2098256 | 57.57682302 | 49.39332431 | 0.474040948 |
| homeostatic | 9dpa | 57.38548866 | 37.18557495 | 47.2855318 | -0.622626 |
| homeostatic | 9dpa | 125.8041857 | 142.5939963 | 134.199091 | 0.177514884 |
| homeostatic | 9dpa | 648.9634896 | 577.7477421 | 613.3556158 | -0.168988721 |
| homeostatic | 9dpa | 49.65337804 | 24.87407827 | 37.26372816 | -1.002051131 |
| homeostatic | 9dpa | 88.844111 | 64.00063854 | 76.42237477 | -0.470691032 |
| homeostatic | 9dpa | 157.7212256 | 42.59239211 | 100.1568089 | -1.888381065 |
| homeostatic | 9dpa | 41.60777456 | 22.80428152 | 32.20602804 | -0.867569864 |
| homeostatic | 9dpa | 176.361083 | 123.7561248 | 150.0586039 | -0.508396691 |
| homeostatic | 9dpa | 125.4217618 | 110.1059812 | 117.7638715 | -0.181723221 |
| homeostatic | 9dpa | 51.38754098 | 36.53043894 | 43.95898996 | -0.484431251 |
| homeostatic | 9dpa | 17.89202491 | 63.54390218 | 40.71796354 | 1.827960795 |
| homeostatic | 9dpa | 218.9363906 | 178.2463456 | 198.5913681 | -0.299329756 |
| homeostatic | 9dpa | 143.3140465 | 129.5756283 | 136.4448374 | -0.147047653 |
| homeostatic | 9dpa | 15.83703891 | 25.97002299 | 20.90353095 | 0.721764624 |
| homeostatic | 9dpa | 105.204127 | 84.44685855 | 94.82549279 | -0.321619707 |
| homeostatic | 9dpa | 101.2017515 | 91.72333659 | 96.46254404 | -0.152457446 |
| homeostatic | 9dpa | 423.4569327 | 455.077392 | 439.2671623 | 0.102998741 |
| homeostatic | 9dpa | 34.03897235 | 6.845630253 | 20.4423013 | -2.303948565 |
| homeostatic | 9dpa | 259.6769432 | 281.8161681 | 270.7465556 | 0.121734447 |
| homeostatic | 9dpa | 144.6046519 | 134.7239233 | 139.6642876 | -0.106577008 |
| homeostatic | 9dpa | 67.47995643 | 25.41306053 | 46.44650848 | -1.407181078 |
| homeostatic | 9dpa | 186.8440967 | 164.5348259 | 175.6894613 | -0.184815306 |
| homeostatic | 9dpa | 171.4727184 | 206.5861162 | 189.0294173 | 0.271787437 |
| homeostatic | 9dpa | 35.19311461 | 7.106652479 | 21.14988354 | -2.309767491 |
| homeostatic | 9dpa | 187.3125099 | 150.6463876 | 168.9794488 | -0.312764293 |
| homeostatic | 9dpa | 19608.34995 | 21330.43227 | 20469.39111 | 0.121493764 |
| homeostatic | 9dpa | 56.24111547 | 65.870453 | 61.05578423 | 0.21792939 |
| homeostatic | 9dpa | 1298.884396 | 993.9097735 | 1146.397085 | -0.386419049 |
| homeostatic | 9dpa | 336.6050573 | 297.013576 | 316.8093167 | -0.181939922 |
| homeostatic | 9dpa | 54.50166249 | 37.45601155 | 45.97883702 | -0.549222507 |
| homeostatic | 9dpa | 92.12019139 | 57.4477618 | 74.7839766 | -0.674898369 |
| homeostatic | 9dpa | 35.9556997 | 75.38976691 | 55.6727333 | 1.064955944 |
| homeostatic | 9dpa | 44.18582806 | 38.21441488 | 41.20012147 | -0.226236929 |
| homeostatic | 9dpa | 49.21819336 | 62.85380783 | 56.0360006 | 0.33914764 |
| homeostatic | 9dpa | 22.1322061 | 29.96851604 | 26.05036107 | 0.454427367 |

| | | | | | |
|---|---|---|---|---|---|
| homeostatic | 9dpa | 16.52145236 | 43.59262481 | 30.05703859 | 1.396946752 |
| homeostatic | 9dpa | 82.93233207 | 61.18029406 | 72.05631306 | -0.448555383 |
| homeostatic | 9dpa | 440.4391873 | 352.7108311 | 396.5750092 | -0.322976004 |
| homeostatic | 9dpa | 74.97690467 | 64.9606833 | 69.96879398 | -0.209959117 |
| homeostatic | 9dpa | 3371.902411 | 3820.744781 | 3596.323596 | 0.180591989 |
| homeostatic | 9dpa | 35.2660769 | 30.07438939 | 32.67023315 | -0.235839331 |
| homeostatic | 9dpa | 50.31861367 | 43.13977868 | 46.72919617 | -0.236518474 |
| homeostatic | 9dpa | 73.47338759 | 142.9896736 | 108.2315306 | 0.959360036 |
| homeostatic | 9dpa | 1203.56469 | 1271.606341 | 1237.585516 | 0.080941454 |
| homeostatic | 9dpa | 155.6103993 | 127.9068898 | 141.7586445 | -0.282838973 |
| homeostatic | 9dpa | 88.71397165 | 31.01928929 | 59.86663047 | -1.51981154 |
| homeostatic | 9dpa | 51.10618313 | 39.07292074 | 45.08955194 | -0.389784636 |
| homeostatic | 9dpa | 6.398915218 | 31.3789603 | 18.88893776 | 2.296920689 |
| homeostatic | 9dpa | 559.9400992 | 603.4175048 | 581.678802 | 0.107420702 |
| homeostatic | 9dpa | 600.0642941 | 669.8186548 | 634.9414745 | 0.158368842 |
| homeostatic | 9dpa | 53.37353256 | 70.56577984 | 61.9696562 | 0.40398886 |
| homeostatic | 9dpa | 75.58361135 | 89.61372311 | 82.59866723 | 0.242173631 |
| homeostatic | 9dpa | 19.66745757 | 31.04502035 | 25.35623896 | 0.646980651 |
| homeostatic | 9dpa | 12.1285791 | 41.78896344 | 26.95877127 | 1.78455189 |
| homeostatic | 9dpa | 46.57762783 | 85.49174661 | 66.03468722 | 0.873637142 |
| homeostatic | 9dpa | 28.27321844 | 16.68632574 | 22.47977209 | -0.754082793 |
| homeostatic | 9dpa | 346.9408219 | 261.4445038 | 304.1926629 | -0.40796513 |
| homeostatic | 9dpa | 153.5274469 | 172.1416524 | 162.8345497 | 0.163777629 |
| homeostatic | 9dpa | 83.22271436 | 71.69780605 | 77.4602602 | -0.214864685 |
| homeostatic | 9dpa | 73.2258683 | 97.11046582 | 85.16816706 | 0.410108927 |
| homeostatic | 9dpa | 77.69961343 | 41.40476538 | 59.5521894 | -0.905884464 |
| homeostatic | 9dpa | 194.0459696 | 157.0854399 | 175.5657047 | -0.301018582 |
| homeostatic | 9dpa | 232.5460882 | 292.6553969 | 262.6007425 | 0.33193888 |
| homeostatic | 9dpa | 401.4332553 | 479.7928374 | 440.6130463 | 0.257833505 |
| homeostatic | 9dpa | 32.12604067 | 13.6860445 | 22.90604258 | -1.238610688 |
| homeostatic | 9dpa | 814.0385902 | 849.2503282 | 831.6444592 | 0.061803238 |
| homeostatic | 9dpa | 46.94432457 | 27.98319633 | 37.46376045 | -0.747152548 |
| homeostatic | 9dpa | 528.7141632 | 559.0551471 | 543.8846552 | 0.081634249 |
| homeostatic | 9dpa | 336.5055944 | 384.122693 | 360.3141437 | 0.188192308 |
| homeostatic | 9dpa | 58.41644752 | 41.4025539 | 49.90950071 | -0.502698459 |
| homeostatic | 9dpa | 161.2725136 | 113.3980661 | 137.3352898 | -0.507969544 |
| homeostatic | 9dpa | 306.5225612 | 259.0252135 | 282.7738873 | -0.241489736 |
| homeostatic | 9dpa | 187.0094053 | 170.7004506 | 178.854928 | -0.139095453 |
| homeostatic | 9dpa | 46.73716865 | 35.83466663 | 41.28591764 | -0.361582689 |
| homeostatic | 9dpa | 45.21635973 | 17.8921446 | 31.55425216 | -1.334044072 |
| homeostatic | 9dpa | 61.62257129 | 37.82999104 | 49.72628117 | -0.698620695 |
| homeostatic | 9dpa | 835.2496932 | 1206.664977 | 1020.957335 | 0.530855283 |
| homeostatic | 9dpa | 227.776068 | 198.4040297 | 213.0900488 | -0.199403068 |
| homeostatic | 9dpa | 17.77386585 | 44.31276612 | 31.04331599 | 1.318575861 |
| homeostatic | 9dpa | 65.05357943 | 45.3841919 | 55.21888567 | -0.514270509 |

| | | | | | |
|---|---|---|---|---|---|
| homeostatic | 9dpa | 39.5361088 | 55.73634069 | 47.63622474 | 0.497160284 |
| homeostatic | 9dpa | 1525.455575 | 1616.549433 | 1571.002504 | 0.085064849 |
| homeostatic | 9dpa | 217.4079609 | 150.9923099 | 184.2001354 | -0.524277098 |
| homeostatic | 9dpa | 38.89776729 | 14.65692045 | 26.77734387 | -1.402758935 |
| homeostatic | 9dpa | 37.38133089 | 7.559726365 | 22.47052863 | -2.305184854 |
| homeostatic | 9dpa | 30.82389678 | 15.57545555 | 23.19967616 | -0.995962378 |
| homeostatic | 9dpa | 32.72725048 | 41.22263597 | 36.97494322 | 0.330413277 |
| homeostatic | 9dpa | 406.6105161 | 483.9491632 | 445.2798396 | 0.252728291 |
| homeostatic | 9dpa | 72.52113523 | 62.96631682 | 67.74372603 | -0.196130092 |
| homeostatic | 9dpa | 823.0750255 | 743.2364954 | 783.1557605 | -0.147754649 |
| homeostatic | 9dpa | 21.22945083 | 8.207288565 | 14.7183697 | -1.366833879 |
| homeostatic | 9dpa | 41101.35098 | 45061.15999 | 43081.25548 | 0.132710124 |
| homeostatic | 9dpa | 39.5299674 | 32.5845541 | 36.05726075 | -0.284729247 |
| homeostatic | 9dpa | 69.86048236 | 78.89949556 | 74.37998896 | 0.174282939 |
| homeostatic | 9dpa | 50.72545601 | 24.54830292 | 37.63687947 | -1.043882208 |
| homeostatic | 9dpa | 148.7075188 | 76.38272745 | 112.5451231 | -0.962237076 |
| homeostatic | 9dpa | 32.83959047 | 27.45718094 | 30.1483857 | -0.270106201 |
| homeostatic | 9dpa | 188.7566353 | 172.2284197 | 180.4925275 | -0.125606022 |
| homeostatic | 9dpa | 196.674085 | 259.8167075 | 228.2453962 | 0.399366391 |
| homeostatic | 9dpa | 954.6854782 | 997.7075304 | 976.1965043 | 0.066707506 |
| homeostatic | 9dpa | 23.90291254 | 121.0091408 | 72.45602669 | 2.33849403 |
| homeostatic | 9dpa | 37.23494578 | 26.18440596 | 31.70967587 | -0.504499578 |
| homeostatic | 9dpa | 107.2768967 | 80.98014133 | 94.12851902 | -0.409352661 |
| homeostatic | 9dpa | 45.96417767 | 35.0687614 | 40.51646953 | -0.385225634 |
| homeostatic | 9dpa | 326.0936596 | 375.1411892 | 350.6174244 | 0.204081868 |
| homeostatic | 9dpa | 39.77480372 | 61.53398197 | 50.65439284 | 0.631435273 |
| homeostatic | 9dpa | 4.173205577 | 31.24898998 | 17.71109778 | 2.90686995 |
| homeostatic | 9dpa | 467.3211117 | 561.0535458 | 514.1873287 | 0.262492837 |
| homeostatic | 9dpa | 518.3203988 | 489.5160788 | 503.9182388 | -0.08760887 |
| homeostatic | 9dpa | 15.43295138 | 33.07982016 | 24.25638577 | 1.097476212 |
| homeostatic | 9dpa | 54.50378255 | 47.38481012 | 50.94429633 | -0.205552813 |
| homeostatic | 9dpa | 15.25338798 | 54.20775458 | 34.73057128 | 1.830871106 |
| homeostatic | 9dpa | 47.70827969 | 41.14647905 | 44.42737937 | -0.204848177 |
| homeostatic | 9dpa | 67.05971076 | 46.43978377 | 56.74974726 | -0.5309665 |
| homeostatic | 9dpa | 90.44150642 | 71.77709561 | 81.10930101 | -0.33375245 |
| homeostatic | 9dpa | 204.9322575 | 174.9006486 | 189.916453 | -0.22836785 |
| homeostatic | 9dpa | 144.8434898 | 20.16948173 | 82.50648578 | -2.846186256 |
| homeostatic | 9dpa | 451.7095852 | 388.4687259 | 420.0891555 | -0.216419141 |
| homeostatic | 9dpa | 290.5554213 | 264.916586 | 277.7360037 | -0.136542186 |
| homeostatic | 9dpa | 622.8922361 | 560.7258517 | 591.8090439 | -0.153237512 |
| homeostatic | 9dpa | 81.56975705 | 66.14260236 | 73.85617971 | -0.308626124 |
| homeostatic | 9dpa | 68.97900748 | 42.36497354 | 55.67199051 | -0.708636455 |
| homeostatic | 9dpa | 18.41325046 | 35.7922204 | 27.10273543 | 0.962312042 |
| homeostatic | 9dpa | 40.74719005 | 31.28139236 | 36.0142912 | -0.391220069 |
| homeostatic | 9dpa | 40.48725854 | 35.08476859 | 37.78601356 | -0.219872012 |

| | | | | | |
|---|---|---|---|---|---|
| homeostatic | 9dpa | 78.91633683 | 91.56110138 | 85.2387191 | 0.203413745 |
| homeostatic | 9dpa | 222.1921391 | 260.2537137 | 241.2229264 | 0.226196383 |
| homeostatic | 9dpa | 27.19622661 | 7.6742399 | 17.43523326 | -1.823660864 |
| homeostatic | 9dpa | 32.37155784 | 26.6704517 | 29.52100477 | -0.253798311 |
| homeostatic | 9dpa | 261.2677661 | 200.8188795 | 231.0433228 | -0.381547887 |
| homeostatic | 9dpa | 40.60387419 | 56.97598238 | 48.78992829 | 0.477660963 |
| homeostatic | 9dpa | 96.41341086 | 130.537393 | 113.4754019 | 0.438910142 |
| homeostatic | 9dpa | 151.3858457 | 206.2218142 | 178.8038299 | 0.446966683 |
| homeostatic | 9dpa | 1120.364435 | 1214.263958 | 1167.314196 | 0.116220381 |
| homeostatic | 9dpa | 27.96188562 | 5.583798376 | 16.772842 | -2.326274962 |
| homeostatic | 9dpa | 70.60761219 | 9.517095717 | 40.06235396 | -2.886711991 |
| homeostatic | 9dpa | 16.47981693 | 41.39843103 | 28.93912398 | 1.330220923 |
| homeostatic | 9dpa | 176.8442459 | 202.4848661 | 189.664556 | 0.193124827 |
| homeostatic | 9dpa | 148.1084948 | 136.152629 | 142.1305619 | -0.11756899 |
| homeostatic | 9dpa | 33.9288658 | 25.9782425 | 29.95355415 | -0.389558502 |
| homeostatic | 9dpa | 6.313976896 | 46.91646026 | 26.61521858 | 2.889961225 |
| homeostatic | 9dpa | 186.8471458 | 219.3089132 | 203.0780295 | 0.229096997 |
| homeostatic | 9dpa | 49.41905223 | 59.10485524 | 54.26195374 | 0.26143958 |
| homeostatic | 9dpa | 99.16459918 | 20.53689076 | 59.85074497 | -2.268306818 |
| homeostatic | 9dpa | 13.30445132 | 63.16612729 | 38.2352893 | 2.244574945 |
| homeostatic | 9dpa | 37.8080991 | 49.28256035 | 43.54532972 | 0.375935241 |
| homeostatic | 9dpa | 301.6458922 | 255.2835854 | 278.4647388 | -0.241421739 |
| homeostatic | 9dpa | 55.92213853 | 38.94400835 | 47.43307344 | -0.520207307 |
| homeostatic | 9dpa | 121.7227402 | 16.52969256 | 69.12621638 | -2.878021773 |
| homeostatic | 9dpa | 34.87065511 | 25.44741807 | 30.15903659 | -0.445164889 |
| homeostatic | 9dpa | 68.42894472 | 76.85651089 | 72.64272781 | 0.1664566 |
| homeostatic | 9dpa | 12.28532619 | 42.01281726 | 27.14907172 | 1.775717803 |
| homeostatic | 9dpa | 38.9311215 | 10.9878435 | 24.9594825 | -1.817562569 |
| homeostatic | 9dpa | 142.4842109 | 166.7519858 | 154.6180983 | 0.225428945 |
| homeostatic | 9dpa | 22.91482344 | 44.89512244 | 33.90497294 | 0.970974885 |
| homeostatic | 9dpa | 32.539797 | 50.51050798 | 41.52515249 | 0.633844251 |
| homeostatic | 9dpa | 52.59109014 | 14.63124371 | 33.61116692 | -1.845730644 |
| homeostatic | 9dpa | 3.338564462 | 24.85526746 | 14.09691596 | 2.89843892 |
| homeostatic | 9dpa | 44.15720385 | 31.87935212 | 38.01827798 | -0.462168607 |
| homeostatic | 9dpa | 64.84510841 | 87.27568652 | 76.06039746 | 0.434357552 |
| homeostatic | 9dpa | 32.27050754 | 9.066779376 | 20.66864346 | -1.827923344 |
| homeostatic | 9dpa | 20.2668372 | 104.7143803 | 62.49060876 | 2.369416781 |
| homeostatic | 9dpa | 75.41269443 | 86.58964886 | 81.00117165 | 0.208672443 |
| homeostatic | 9dpa | 356.1115286 | 459.6004334 | 407.855981 | 0.369268852 |
| homeostatic | 9dpa | 25.69835218 | 7.493986177 | 16.59616918 | -1.77084447 |
| homeostatic | 9dpa | 344.6726847 | 371.0304539 | 357.8515693 | 0.102849914 |
| homeostatic | 9dpa | 221.7191522 | 258.8675914 | 240.2933718 | 0.219906241 |
| homeostatic | 9dpa | 68.04432278 | 79.73527558 | 73.88979918 | 0.222950978 |
| homeostatic | 9dpa | 2805.471203 | 3133.778415 | 2969.624809 | 0.15976057 |
| homeostatic | 9dpa | 89.95443867 | 64.31933646 | 77.13688757 | -0.475934096 |

| | | | | | |
|---|---|---|---|---|---|
| homeostatic | 9dpa | 74.55393061 | 46.06781236 | 60.31087148 | -0.69413364 |
| homeostatic | 9dpa | 47.53935966 | 40.27976385 | 43.90956176 | -0.254874363 |
| homeostatic | 9dpa | 29.01757797 | 5.837607393 | 17.42759268 | -2.315218624 |
| homeostatic | 9dpa | 641.943703 | 570.7361502 | 606.3399266 | -0.169507698 |
| homeostatic | 9dpa | 419.1712198 | 371.1721882 | 395.171704 | -0.173582917 |
| homeostatic | 9dpa | 55.61803565 | 15.74152122 | 35.67977843 | -1.823601308 |
| homeostatic | 9dpa | 38.77192344 | 32.94178816 | 35.8568558 | -0.25146394 |
| homeostatic | 9dpa | 211.3000186 | 184.2823449 | 197.7911818 | -0.194880889 |
| homeostatic | 9dpa | 21.10715363 | 31.68583798 | 26.39649581 | 0.582826429 |
| homeostatic | 9dpa | 442.3184215 | 391.9026202 | 417.1105208 | -0.174143736 |
| homeostatic | 9dpa | 120.1645027 | 206.4203348 | 163.2924187 | 0.779521753 |
| homeostatic | 9dpa | 64.29041873 | 129.4144079 | 96.85241334 | 1.010706852 |
| homeostatic | 9dpa | 220.076579 | 153.2320762 | 186.6543276 | -0.522778383 |
| homeostatic | 9dpa | 19.43110707 | 32.90106075 | 26.16608391 | 0.76307357 |
| homeostatic | 9dpa | 8773.95613 | 9669.037621 | 9221.496876 | 0.140337466 |
| homeostatic | 9dpa | 55.25502497 | 26.70608391 | 40.98055444 | -1.049027904 |
| homeostatic | 9dpa | 149.2115414 | 165.1756987 | 157.1936201 | 0.155500572 |
| homeostatic | 9dpa | 403.8328468 | 355.3553525 | 379.5940997 | -0.181625623 |
| homeostatic | 9dpa | 109.5886986 | 14.97473201 | 62.28171531 | -2.872151075 |
| homeostatic | 9dpa | 70.69514896 | 9.644742649 | 40.16994581 | -2.874790849 |
| homeostatic | 9dpa | 95.6970864 | 149.606154 | 122.6516202 | 0.644005726 |
| homeostatic | 9dpa | 378.2449767 | 411.6553258 | 394.9501512 | 0.117725419 |
| homeostatic | 9dpa | 116.5269897 | 43.93141103 | 80.22920034 | -1.405915373 |
| homeostatic | 9dpa | 116.5269897 | 43.93141103 | 80.22920034 | -1.405915373 |
| homeostatic | 9dpa | 42.73360357 | 59.30667119 | 51.02013738 | 0.47603734 |
| homeostatic | 9dpa | 98.52736938 | 76.37756804 | 87.45246871 | -0.367814672 |
| homeostatic | 9dpa | 162.4515043 | 229.4081889 | 195.9298466 | 0.497502573 |
| homeostatic | 9dpa | 29.13578671 | 21.57697651 | 25.35638161 | -0.425578097 |
| homeostatic | 9dpa | 57.30551831 | 12.02159459 | 34.66355645 | -2.247226945 |
| homeostatic | 9dpa | 134.3596262 | 167.5060027 | 150.9328145 | 0.315592463 |
| homeostatic | 9dpa | 103.9703757 | 82.38769642 | 93.17903603 | -0.339898044 |
| homeostatic | 9dpa | 48.90018552 | 58.91072337 | 53.90545444 | 0.270687717 |
| homeostatic | 9dpa | 54.01424286 | 88.58617498 | 71.30020892 | 0.712754933 |
| homeostatic | 9dpa | 85.46586644 | 94.84009873 | 90.15298258 | 0.147784322 |
| homeostatic | 9dpa | 60.3005484 | 52.54057526 | 56.42056183 | -0.191729222 |
| homeostatic | 9dpa | 164.9593166 | 141.50492 | 153.2321183 | -0.222333361 |
| homeostatic | 9dpa | 216.7809878 | 193.4297178 | 205.1053528 | -0.162290113 |
| homeostatic | 9dpa | 520.3374834 | 576.5585532 | 548.4480183 | 0.148697847 |
| homeostatic | 9dpa | 275.5806987 | 314.4328216 | 295.0067601 | 0.186009354 |
| homeostatic | 9dpa | 62.74032965 | 74.82907154 | 68.7847006 | 0.26003009 |
| homeostatic | 9dpa | 388.8311674 | 442.70587 | 415.7685187 | 0.188140117 |
| homeostatic | 9dpa | 44.9654177 | 85.0916242 | 65.02852095 | 0.920054841 |
| homeostatic | 9dpa | 54.52792014 | 116.9239613 | 85.72594073 | 1.100249898 |
| homeostatic | 9dpa | 116.568368 | 103.225249 | 109.8968085 | -0.183336228 |
| homeostatic | 9dpa | 250.1155617 | 221.6470742 | 235.881318 | -0.172144026 |

| | | | | | |
|---|---|---|---|---|---|
| homeostatic | 9dpa | 5858.076574 | 6850.034634 | 6354.055604 | 0.225752477 |
| homeostatic | 9dpa | 82.99002408 | 45.12819384 | 64.05910896 | -0.877220058 |
| homeostatic | 9dpa | 171.3947991 | 187.628075 | 179.5114371 | 0.126427105 |
| homeostatic | 9dpa | 99.66803879 | 110.3062891 | 104.987164 | 0.145994031 |
| homeostatic | 9dpa | 291.3015694 | 229.4551975 | 260.3783835 | -0.342670634 |
| homeostatic | 9dpa | 40.83924699 | 47.69479555 | 44.26702127 | 0.206224203 |
| homeostatic | 9dpa | 5.45645617 | 27.0729324 | 16.26469428 | 2.309697946 |
| homeostatic | 9dpa | 75.07869452 | 88.31583935 | 81.69726694 | 0.230115297 |
| homeostatic | 9dpa | 274.2210552 | 292.0105839 | 283.1158196 | 0.090069107 |
| homeostatic | 9dpa | 60.5326891 | 40.32827171 | 50.43048041 | -0.577528606 |
| homeostatic | 9dpa | 34.71142686 | 26.80533831 | 30.75838258 | -0.391632936 |
| homeostatic | 9dpa | 63.58670283 | 31.14424545 | 47.36547414 | -1.032017631 |
| homeostatic | 9dpa | 83.80507838 | 57.17271816 | 70.48889827 | -0.548003021 |
| homeostatic | 9dpa | 97.60858042 | 186.1428472 | 141.8757138 | 0.931460196 |
| homeostatic | 9dpa | 9969.90009 | 10332.08544 | 10150.99276 | 0.051569861 |
| homeostatic | 9dpa | 1168.724345 | 1051.746374 | 1110.23536 | -0.151025122 |
| homeostatic | 9dpa | 95.88538013 | 79.3074408 | 87.59641047 | -0.282648637 |
| homeostatic | 9dpa | 94.83121798 | 86.5552039 | 90.69321094 | -0.143897179 |
| homeostatic | 9dpa | 712.460637 | 681.8508891 | 697.1557631 | -0.06583052 |
| homeostatic | 9dpa | 51.88864198 | 35.58409822 | 43.7363701 | -0.53332579 |
| homeostatic | 9dpa | 1416.829296 | 1268.399743 | 1342.614519 | -0.160639107 |
| homeostatic | 9dpa | 41.30807257 | 26.60760104 | 33.95783681 | -0.63577492 |
| homeostatic | 9dpa | 120.0502441 | 139.3144935 | 129.6823688 | 0.214044869 |
| homeostatic | 9dpa | 67.96856056 | 60.85792311 | 64.41324184 | -0.162328704 |
| homeostatic | 9dpa | 15.57996749 | 53.45092393 | 34.51544571 | 1.780007522 |
| homeostatic | 9dpa | 56.91289766 | 104.1975782 | 80.55523791 | 0.872515939 |
| homeostatic | 9dpa | 31.33679541 | 21.09633224 | 26.21656382 | -0.584787918 |
| homeostatic | 9dpa | 470.0752681 | 367.3469099 | 418.711089 | -0.355739828 |
| homeostatic | 9dpa | 8618.214068 | 9081.537428 | 8849.875748 | 0.075665753 |
| homeostatic | 9dpa | 35.62805124 | 7.513496619 | 21.57077393 | -2.23641595 |
| homeostatic | 9dpa | 593.3737629 | 636.7625016 | 615.0681323 | 0.099721675 |
| homeostatic | 9dpa | 76.35226472 | 60.15173802 | 68.25200137 | -0.341211202 |
| homeostatic | 9dpa | 434.4172947 | 504.4435493 | 469.430422 | 0.218520344 |
| homeostatic | 9dpa | 40.67854492 | 22.22488332 | 31.45171412 | -0.871572586 |
| homeostatic | 9dpa | 18292.9032 | 19453.12575 | 18873.01448 | 0.088660796 |
| homeostatic | 9dpa | 66.05089897 | 100.5618818 | 83.30639036 | 0.60542636 |
| homeostatic | 9dpa | 38.23482374 | 28.45788223 | 33.34635298 | -0.417544618 |
| homeostatic | 9dpa | 108.7994874 | 87.78844322 | 98.29396531 | -0.320503031 |
| homeostatic | 9dpa | 254.6839486 | 298.7730534 | 276.728501 | 0.230323803 |
| homeostatic | 9dpa | 11.08168336 | 37.30559193 | 24.19363764 | 1.749758325 |
| homeostatic | 9dpa | 229.8397468 | 206.2057449 | 218.0227458 | -0.164232392 |
| homeostatic | 9dpa | 1252.967826 | 1033.0319 | 1142.999863 | -0.279505187 |
| homeostatic | 9dpa | 56.45812488 | 75.35940173 | 65.90876331 | 0.411838101 |
| homeostatic | 9dpa | 82.84481087 | 16.94424486 | 49.89452787 | -2.287530604 |
| homeostatic | 9dpa | 55.92168503 | 16.1765945 | 36.04913976 | -1.788189136 |

| | | | | | |
|---|---|---|---|---|---|
| homeostatic | 9dpa | 62.56582676 | 71.13610922 | 66.85096799 | 0.186454818 |
| homeostatic | 9dpa | 111.8320465 | 101.3308948 | 106.5814707 | -0.139406277 |
| homeostatic | 9dpa | 97.33683509 | 109.3395645 | 103.3381998 | 0.177416738 |
| homeostatic | 9dpa | 19.66911171 | 40.02574055 | 29.84742613 | 1.025287855 |
| homeostatic | 9dpa | 36.33640313 | 22.78328607 | 29.5598446 | -0.687387935 |
| homeostatic | 9dpa | 44.39071633 | 124.9548862 | 84.67280124 | 1.49204394 |
| homeostatic | 9dpa | 222.3863781 | 251.8820639 | 237.134221 | 0.181470185 |
| homeostatic | 9dpa | 450.5874036 | 489.2843656 | 469.9358846 | 0.117641558 |
| homeostatic | 9dpa | 205.8207577 | 106.0933709 | 155.9570643 | -0.955621035 |
| homeostatic | 9dpa | 108.1387547 | 122.2826825 | 115.2107186 | 0.182501762 |
| homeostatic | 9dpa | 59.27494547 | 66.56433985 | 62.91964266 | 0.155304561 |
| homeostatic | 9dpa | 125.8642591 | 46.16733751 | 86.01579828 | -1.44520969 |
| homeostatic | 9dpa | 153.9357622 | 225.227171 | 189.5814666 | 0.551114 |
| homeostatic | 9dpa | 8480.651801 | 9212.83398 | 8846.74289 | 0.119660856 |
| homeostatic | 9dpa | 119.8385529 | 141.3533657 | 130.5959593 | 0.233078272 |
| homeostatic | 9dpa | 1161.311962 | 1449.664795 | 1305.488378 | 0.319341359 |
| homeostatic | 9dpa | 45.05574367 | 30.86793391 | 37.96183879 | -0.540930769 |
| homeostatic | 9dpa | 193.502152 | 209.3599865 | 201.4310692 | 0.113939629 |
| homeostatic | 9dpa | 44.74141571 | 35.99901207 | 40.37021389 | -0.296236785 |
| homeostatic | 9dpa | 580.8820318 | 555.9815073 | 568.4317695 | -0.065510962 |
| homeostatic | 9dpa | 145.2972806 | 41.37423886 | 93.3357597 | -1.811936713 |
| homeostatic | 9dpa | 103.8904084 | 160.4405225 | 132.1654654 | 0.625556737 |
| homeostatic | 9dpa | 371.1247899 | 337.8691578 | 354.4969738 | -0.139315405 |
| homeostatic | 9dpa | 41.55501251 | 19.4533802 | 30.50419636 | -1.092474829 |
| homeostatic | 9dpa | 68.11049103 | 75.93771497 | 72.024103 | 0.170312984 |
| homeostatic | 9dpa | 64.46433008 | 75.36911771 | 69.9167239 | 0.228561676 |
| homeostatic | 9dpa | 336.4959549 | 298.1990057 | 317.3474803 | -0.177246191 |
| homeostatic | 9dpa | 26.05884946 | 38.68324978 | 32.37104962 | 0.56794477 |
| homeostatic | 9dpa | 41.6745622 | 51.6445069 | 46.65953455 | 0.313336967 |
| homeostatic | 9dpa | 192.0505486 | 172.184955 | 182.1177518 | -0.15399139 |
| homeostatic | 9dpa | 115.1149542 | 128.0401423 | 121.5775483 | 0.156222288 |
| homeostatic | 9dpa | 80.62414274 | 70.42393068 | 75.52403671 | -0.185269434 |
| homeostatic | 9dpa | 58.06823921 | 36.75581272 | 47.41202596 | -0.655815918 |
| homeostatic | 9dpa | 57.57818081 | 89.05595887 | 73.31706984 | 0.632558181 |
| homeostatic | 9dpa | 10.38848006 | 39.46302648 | 24.92575327 | 1.9222809 |
| homeostatic | 9dpa | 207.1682907 | 223.4903387 | 215.3293147 | 0.10355752 |
| homeostatic | 9dpa | 117.1731676 | 145.3825357 | 131.2778516 | 0.311702537 |
| homeostatic | 9dpa | 68.37819398 | 107.4635038 | 87.92084888 | 0.650146977 |
| homeostatic | 9dpa | 242.3187525 | 115.9817406 | 179.1502465 | -1.063515304 |
| homeostatic | 9dpa | 63.81723635 | 54.55043262 | 59.18383449 | -0.230256138 |
| homeostatic | 9dpa | 135.961058 | 95.52970985 | 115.7453839 | -0.509807841 |
| homeostatic | 9dpa | 100.3358526 | 38.19760183 | 69.26672722 | -1.393747615 |
| homeostatic | 9dpa | 207.3593939 | 241.1648734 | 224.2621336 | 0.222480495 |
| homeostatic | 9dpa | 17948.52469 | 18838.9221 | 18393.7234 | 0.06999227 |
| homeostatic | 9dpa | 32.85287375 | 16.76666167 | 24.80976771 | -0.97103431 |

| | | | | | |
|---|---|---|---|---|---|
| homeostatic | 9dpa | 66.6374493 | 59.56700513 | 63.10222721 | -0.167601772 |
| homeostatic | 9dpa | 48.38471704 | 65.30645103 | 56.84558404 | 0.434525722 |
| homeostatic | 9dpa | 230.0801254 | 193.1760393 | 211.6280823 | -0.252233835 |
| homeostatic | 9dpa | 31.06093248 | 24.99368291 | 28.02730769 | -0.32486943 |
| homeostatic | 9dpa | 28.00399462 | 19.52254757 | 23.7632711 | -0.538336451 |
| homeostatic | 9dpa | 32.33276871 | 21.24515795 | 26.78896333 | -0.618851875 |
| homeostatic | 9dpa | 713.1692915 | 800.9178125 | 757.043552 | 0.168857121 |
| homeostatic | 9dpa | 205.8761073 | 230.0647191 | 217.9704132 | 0.164335988 |
| homeostatic | 9dpa | 51.93075387 | 25.85185905 | 38.89130646 | -1.008295495 |
| homeostatic | 9dpa | 78.68128336 | 61.38667874 | 70.03398105 | -0.364216692 |
| homeostatic | 9dpa | 28.32063834 | 7.88420469 | 18.10242152 | -1.84136361 |
| homeostatic | 9dpa | 45.70584213 | 23.27458813 | 34.49021513 | -0.982139061 |
| homeostatic | 9dpa | 62.83574416 | 81.30520191 | 72.07047303 | 0.369593282 |
| homeostatic | 9dpa | 73.4001311 | 57.11025788 | 65.25519449 | -0.351829129 |
| homeostatic | 9dpa | 1860.666815 | 2087.943438 | 1974.305127 | 0.165972619 |
| homeostatic | 9dpa | 263.6359213 | 284.1262431 | 273.8810822 | 0.11239315 |
| homeostatic | 9dpa | 290.422764 | 318.4054506 | 304.4141073 | 0.13297549 |
| homeostatic | 9dpa | 454.1444009 | 545.6406058 | 499.8925034 | 0.2634388 |
| homeostatic | 9dpa | 33.80256515 | 21.21779603 | 27.51018059 | -0.657159629 |
| homeostatic | 9dpa | 25.42656246 | 32.93789093 | 29.18222669 | 0.384341158 |
| homeostatic | 9dpa | 51.07950636 | 32.81554064 | 41.9475235 | -0.647827982 |
| homeostatic | 9dpa | 211.3204324 | 235.3123702 | 223.3164013 | 0.151796579 |
| homeostatic | 9dpa | 56.92872564 | 16.58393359 | 36.75632961 | -1.778181059 |
| homeostatic | 9dpa | 76.3788477 | 154.8917542 | 115.6353009 | 1.019618237 |
| homeostatic | 9dpa | 584.6209529 | 617.4905193 | 601.0557361 | 0.079951374 |
| homeostatic | 9dpa | 79.10637288 | 69.445318 | 74.27584544 | -0.19535024 |
| homeostatic | 9dpa | 76.84523314 | 94.15283524 | 85.49903419 | 0.286608308 |
| homeostatic | 9dpa | 322.3043785 | 237.9225326 | 280.1134556 | -0.435864066 |
| homeostatic | 9dpa | 68.32257805 | 60.98537781 | 64.65397793 | -0.176094901 |
| homeostatic | 9dpa | 527.1997014 | 469.6747979 | 498.4372497 | -0.1697071 |
| homeostatic | 9dpa | 19.01769044 | 36.18323446 | 27.60046245 | 0.927030392 |
| homeostatic | 9dpa | 53.10359415 | 65.12382991 | 59.11371203 | 0.291893507 |
| homeostatic | 9dpa | 24.48728807 | 33.07670871 | 28.78199839 | 0.418073923 |
| homeostatic | 9dpa | 34.08159654 | 68.01820245 | 51.04989949 | 0.996213716 |
| homeostatic | 9dpa | 51.44233994 | 78.81266762 | 65.12750378 | 0.612346577 |
| homeostatic | 9dpa | 45.46229183 | 67.41700221 | 56.43964702 | 0.56478523 |
| homeostatic | 9dpa | 40.23683799 | 78.8695821 | 59.55321005 | 0.969782105 |
| homeostatic | 9dpa | 16.24881806 | 56.06916575 | 36.1589919 | 1.785080376 |
| homeostatic | 9dpa | 111.2498266 | 32.10381532 | 71.67682096 | -1.790478973 |
| homeostatic | 9dpa | 201.1831292 | 28.1728009 | 114.677965 | -2.836442227 |
| homeostatic | 9dpa | 113.9991586 | 103.3059598 | 108.6525592 | -0.132987302 |
| homeostatic | 9dpa | 84.00345602 | 96.80686158 | 90.4051588 | 0.200813968 |
| homeostatic | 9dpa | 1063.63609 | 1162.106338 | 1112.871214 | 0.128863835 |
| homeostatic | 9dpa | 3.607986798 | 26.20315086 | 14.90556883 | 2.856161364 |
| homeostatic | 9dpa | 32.46305956 | 26.37746887 | 29.42026422 | -0.297054994 |

| | | | | | |
|---|---|---|---|---|---|
| homeostatic | 9dpa | 13.07895214 | 60.24416537 | 36.66155876 | 2.201350778 |
| homeostatic | 9dpa | 211.4428025 | 255.3120634 | 233.3774329 | 0.2740555 |
| homeostatic | 9dpa | 25.49982201 | 35.38076908 | 30.44029555 | 0.469366368 |
| homeostatic | 9dpa | 52.9221371 | 7.346530027 | 30.13433357 | -2.842980605 |
| homeostatic | 9dpa | 191.7864788 | 98.13845449 | 144.9624667 | -0.965490267 |
| homeostatic | 9dpa | 62.42168953 | 8.68226276 | 35.55197614 | -2.840935024 |
| homeostatic | 9dpa | 176.63722 | 158.5190176 | 167.5781188 | -0.165320431 |
| homeostatic | 9dpa | 76.27115994 | 59.86556724 | 68.06836359 | -0.361083607 |
| homeostatic | 9dpa | 184.8405832 | 200.548995 | 192.6947891 | 0.121655507 |
| homeostatic | 9dpa | 508.4131713 | 545.6997629 | 527.0564671 | 0.098353931 |
| homeostatic | 9dpa | 141.792252 | 70.69432317 | 106.2432876 | -1.004260467 |
| homeostatic | 9dpa | 58.71906763 | 108.0415415 | 83.38030455 | 0.878947349 |
| homeostatic | 9dpa | 12.47189982 | 57.6647211 | 35.06831046 | 2.209326813 |
| homeostatic | 9dpa | 132.3032027 | 89.13754315 | 110.7203729 | -0.568202299 |
| homeostatic | 9dpa | 242.042659 | 191.9962021 | 217.0194305 | -0.33344738 |
| homeostatic | 9dpa | 93.70198484 | 77.34337919 | 85.52268201 | -0.284672938 |
| homeostatic | 9dpa | 38.05610823 | 7.86807953 | 22.96209388 | -2.275405934 |
| homeostatic | 9dpa | 38.0172893 | 138.5182715 | 88.26778038 | 1.864270651 |
| homeostatic | 9dpa | 111.6230684 | 146.3086617 | 128.965865 | 0.385490766 |
| homeostatic | 9dpa | 217.8476332 | 199.8217532 | 208.8346932 | -0.125417562 |
| homeostatic | 9dpa | 87.63067975 | 62.52574499 | 75.07821237 | -0.486227354 |
| homeostatic | 9dpa | 55.794428 | 67.28390303 | 61.53916551 | 0.276039737 |
| homeostatic | 9dpa | 69.67144496 | 60.04840534 | 64.85992515 | -0.213327306 |
| homeostatic | 9dpa | 34.02666258 | 58.91246095 | 46.46956176 | 0.795192401 |
| homeostatic | 9dpa | 73.00895761 | 58.97422672 | 65.99159217 | -0.314119435 |
| homeostatic | 9dpa | 53.8245657 | 62.62086652 | 58.22271611 | 0.223835814 |
| homeostatic | 9dpa | 39.74240719 | 57.41104353 | 48.57672536 | 0.529167069 |
| homeostatic | 9dpa | 35.32507071 | 23.37333482 | 29.34920277 | -0.587909588 |
| homeostatic | 9dpa | 254.3188141 | 208.9437066 | 231.6312604 | -0.284151759 |
| homeostatic | 9dpa | 6038.029217 | 5170.807402 | 5604.41831 | -0.223906283 |
| homeostatic | 9dpa | 10.91759376 | 36.34520514 | 23.63139945 | 1.73389908 |
| homeostatic | 9dpa | 90.7979946 | 63.96391288 | 77.38095374 | -0.500229674 |
| homeostatic | 9dpa | 184.6465188 | 65.09627112 | 124.8713949 | -1.505136964 |
| homeostatic | 9dpa | 154.9730093 | 126.9172267 | 140.945118 | -0.284534445 |
| homeostatic | 9dpa | 150.5409994 | 167.1414264 | 158.8412129 | 0.14374567 |
| homeostatic | 9dpa | 182.3037394 | 196.0576435 | 189.1806915 | 0.105550656 |
| homeostatic | 9dpa | 264.9214868 | 252.1091599 | 258.5153233 | -0.080859631 |
| homeostatic | 9dpa | 40.23774829 | 56.11021039 | 48.17397934 | 0.487863267 |
| homeostatic | 9dpa | 176.4639882 | 25.12709269 | 100.7955404 | -2.812351325 |
| homeostatic | 9dpa | 158.1519423 | 79.06756665 | 118.6097545 | -1.001192598 |
| homeostatic | 9dpa | 41.76502846 | 60.11870633 | 50.9418674 | 0.51876204 |
| homeostatic | 9dpa | 37.14245725 | 44.55543641 | 40.84894683 | 0.264296208 |
| homeostatic | 9dpa | 7.215973596 | 51.60186979 | 29.40892169 | 2.835582801 |
| homeostatic | 9dpa | 32.33248176 | 40.40430373 | 36.36839275 | 0.322078571 |
| homeostatic | 9dpa | 133.1920771 | 88.94754455 | 111.0698108 | -0.581048717 |

| | | | | | |
|---|---|---|---|---|---|
| homeostatic | 9dpa | 76.38119359 | 91.13890895 | 83.76005127 | 0.257107299 |
| homeostatic | 9dpa | 47.00153861 | 58.79405742 | 52.89779802 | 0.327915736 |
| homeostatic | 9dpa | 390.0255587 | 355.0915295 | 372.5585441 | -0.13891901 |
| homeostatic | 9dpa | 199.6857535 | 220.7814702 | 210.2336118 | 0.146463125 |
| homeostatic | 9dpa | 61.64954288 | 25.2331 | 43.44132144 | -1.286189723 |
| homeostatic | 9dpa | 51.7165973 | 97.55430267 | 74.63544999 | 0.91642764 |
| homeostatic | 9dpa | 5616.104111 | 5990.343005 | 5803.223558 | 0.093194249 |
| homeostatic | 9dpa | 1020.980028 | 954.9986454 | 987.9893368 | -0.095351123 |
| homeostatic | 9dpa | 93.83343042 | 35.6633114 | 64.74837091 | -1.392891384 |
| homeostatic | 9dpa | 17.22290051 | 35.00733236 | 26.11511644 | 1.019501421 |
| homeostatic | 9dpa | 51.46477412 | 61.5488486 | 56.50681136 | 0.255196542 |
| homeostatic | 9dpa | 685.0471483 | 544.5700271 | 614.8085877 | -0.331920561 |
| homeostatic | 9dpa | 10.93554028 | 26.75988346 | 18.84771187 | 1.293037645 |
| homeostatic | 9dpa | 45.93418143 | 31.13531978 | 38.53475061 | -0.56490827 |
| homeostatic | 9dpa | 22.26525919 | 32.98261078 | 27.62393499 | 0.573768522 |
| homeostatic | 9dpa | 87.53916556 | 55.02755522 | 71.28336039 | -0.665922358 |
| homeostatic | 9dpa | 119.3010336 | 95.47553331 | 107.3882835 | -0.321682114 |
| homeostatic | 9dpa | 35.85858266 | 13.5374126 | 24.69799763 | -1.407551156 |
| homeostatic | 9dpa | 169.9103817 | 154.3395157 | 162.1249487 | -0.13256239 |
| homeostatic | 9dpa | 69.65104531 | 49.66206211 | 59.65655371 | -0.493437763 |
| homeostatic | 9dpa | 69.65104531 | 49.66206211 | 59.65655371 | -0.493437763 |
| homeostatic | 9dpa | 69.65104531 | 49.66206211 | 59.65655371 | -0.493437763 |
| homeostatic | 9dpa | 69.65104531 | 49.66206211 | 59.65655371 | -0.493437763 |
| homeostatic | 9dpa | 83.77626879 | 108.3190655 | 96.04766716 | 0.371799756 |
| homeostatic | 9dpa | 18.58139991 | 89.26241726 | 53.92190858 | 2.264761371 |
| homeostatic | 9dpa | 40.88136936 | 27.2973926 | 34.08938098 | -0.578644459 |
| homeostatic | 9dpa | 168.6396964 | 62.42076776 | 115.5302321 | -1.435277206 |
| homeostatic | 9dpa | 28.88418219 | 4.007198197 | 16.44569019 | -2.83974542 |
| homeostatic | 9dpa | 599.0370152 | 657.0492628 | 628.043139 | 0.133397302 |
| homeostatic | 9dpa | 243.314131 | 215.9958953 | 229.6550131 | -0.175094191 |
| homeostatic | 9dpa | 24.32449743 | 11.56511195 | 17.94480469 | -1.067626929 |
| homeostatic | 9dpa | 13.82709947 | 27.47754465 | 20.65232206 | 0.994039411 |
| homeostatic | 9dpa | 51.13551356 | 36.93920602 | 44.03735979 | -0.464169421 |
| homeostatic | 9dpa | 154.9703066 | 132.094913 | 143.5326098 | -0.234703886 |
| homeostatic | 9dpa | 196.2366065 | 167.2412927 | 181.7389496 | -0.230041934 |
| homeostatic | 9dpa | 115.9609393 | 55.23208547 | 85.59651241 | -1.068053058 |
| homeostatic | 9dpa | 3254.373736 | 4495.27389 | 3874.823813 | 0.465905502 |
| homeostatic | 9dpa | 43.15004313 | 116.6958902 | 79.92296666 | 1.434883177 |
| homeostatic | 9dpa | 394.6286322 | 347.3298233 | 370.9792277 | -0.188449431 |
| homeostatic | 9dpa | 114.7530885 | 221.7459382 | 168.2495133 | 0.949890726 |
| homeostatic | 9dpa | 35.32018883 | 57.95839003 | 46.63928943 | 0.711623085 |
| homeostatic | 9dpa | 80.81936333 | 55.71361059 | 68.26648696 | -0.536387165 |
| homeostatic | 9dpa | 265.0889682 | 180.6761802 | 222.8825742 | -0.551386353 |
| homeostatic | 9dpa | 468.0479638 | 364.4007053 | 416.2243346 | -0.362376026 |
| homeostatic | 9dpa | 44.73761414 | 90.42896383 | 67.58328899 | 1.014074501 |

| | | | | | |
|---|---|---|---|---|---|
| homeostatic | 9dpa | 75.92776705 | 101.5165041 | 88.72213557 | 0.417241768 |
| homeostatic | 9dpa | 38.87134632 | 28.49658952 | 33.68396792 | -0.441828517 |
| homeostatic | 9dpa | 27.14436762 | 32.63126336 | 29.88781549 | 0.273712077 |
| homeostatic | 9dpa | 68.68053782 | 9.685899405 | 39.18321861 | -2.825571457 |
| homeostatic | 9dpa | 6675.981454 | 7863.610375 | 7269.795914 | 0.236272576 |
| homeostatic | 9dpa | 149.8127221 | 104.63958 | 127.2261511 | -0.515763737 |
| homeostatic | 9dpa | 22.58880488 | 33.81806107 | 28.20343297 | 0.574831975 |
| homeostatic | 9dpa | 262.021171 | 286.3781142 | 274.1996426 | 0.125151659 |
| homeostatic | 9dpa | 447.7859546 | 417.3637029 | 432.5748288 | -0.10119606 |
| homeostatic | 9dpa | 814.5661222 | 849.1208375 | 831.8434799 | 0.058378631 |
| homeostatic | 9dpa | 14.29071854 | 66.6314411 | 40.46107982 | 2.221425072 |
| homeostatic | 9dpa | 74.21034044 | 35.73371831 | 54.97202937 | -1.054861193 |
| homeostatic | 9dpa | 91.08312264 | 25.78452155 | 58.43382209 | -1.822851797 |
| homeostatic | 9dpa | 520.6543162 | 471.0779994 | 495.8661578 | -0.144393672 |
| homeostatic | 9dpa | 96.53820825 | 27.01518284 | 61.77669554 | -1.837635686 |
| homeostatic | 9dpa | 28.88065502 | 40.91622709 | 34.89844106 | 0.501788537 |
| homeostatic | 9dpa | 162.4702175 | 182.3047898 | 172.3875037 | 0.171882223 |
| homeostatic | 9dpa | 237.8266682 | 201.7465966 | 219.7866324 | -0.236670987 |
| homeostatic | 9dpa | 34.62810064 | 46.07456473 | 40.35133269 | 0.409553877 |
| homeostatic | 9dpa | 76.58740007 | 121.6873061 | 99.13735311 | 0.667133565 |
| homeostatic | 9dpa | 25.97022596 | 14.86380591 | 20.41701594 | -0.812056975 |
| homeostatic | 9dpa | 2336.906621 | 2209.180636 | 2273.043629 | -0.08150135 |
| homeostatic | 9dpa | 625.4522303 | 662.7934705 | 644.1228504 | 0.085837828 |
| homeostatic | 9dpa | 21.95651546 | 14.70713185 | 18.33182366 | -0.579924886 |
| homeostatic | 9dpa | 18076.18245 | 16814.24683 | 17445.21464 | -0.10426612 |
| homeostatic | 9dpa | 87.93838232 | 64.92882224 | 76.43360228 | -0.432924285 |
| homeostatic | 9dpa | 2312.475221 | 2431.835572 | 2372.155396 | 0.073542929 |
| homeostatic | 9dpa | 136.8925119 | 177.5175043 | 157.2050081 | 0.375747946 |
| homeostatic | 9dpa | 154.5208079 | 76.92084929 | 115.7208286 | -1.007259779 |
| homeostatic | 9dpa | 32.21960952 | 25.9449095 | 29.08225951 | -0.297253435 |
| homeostatic | 9dpa | 46.96061935 | 168.5412088 | 107.7509141 | 1.84280958 |
| homeostatic | 9dpa | 39.61286202 | 52.70937511 | 46.16111856 | 0.406784301 |
| homeostatic | 9dpa | 70.59395878 | 29.04776818 | 49.82086348 | -1.282667206 |
| homeostatic | 9dpa | 98.26568299 | 87.26422884 | 92.76495592 | -0.174355202 |
| homeostatic | 9dpa | 23.46768889 | 52.00480053 | 37.73624471 | 1.149027838 |
| homeostatic | 9dpa | 18.44801848 | 87.99551708 | 53.22176778 | 2.253532959 |
| homeostatic | 9dpa | 204.3295657 | 152.377501 | 178.3535333 | -0.425689404 |
| homeostatic | 9dpa | 144.6513988 | 172.3833959 | 158.5173973 | 0.252415671 |
| homeostatic | 9dpa | 34.04758532 | 25.34537053 | 29.69647793 | -0.430077494 |
| homeostatic | 9dpa | 255.5213453 | 280.1071211 | 267.8142332 | 0.127566002 |
| homeostatic | 9dpa | 85.93703138 | 75.29424987 | 80.61564062 | -0.193804987 |
| homeostatic | 9dpa | 56.76451995 | 8.032209262 | 32.3983646 | -2.820722967 |
| homeostatic | 9dpa | 478.7736725 | 509.6759797 | 494.2248261 | 0.090646068 |
| homeostatic | 9dpa | 14.09545574 | 27.65111083 | 20.87328328 | 0.962051764 |
| homeostatic | 9dpa | 68.21662873 | 87.92105068 | 78.0688397 | 0.364348142 |

| | | | | | |
|---|---|---|---|---|---|
| homeostatic | 9dpa | 67.65483663 | 51.53087728 | 59.59285695 | -0.386050194 |
| homeostatic | 9dpa | 44.77315362 | 31.52664137 | 38.1498975 | -0.515583597 |
| homeostatic | 9dpa | 88.22760295 | 68.50237515 | 78.36498905 | -0.361396722 |
| homeostatic | 9dpa | 36.74319531 | 68.23024122 | 52.48671827 | 0.890689518 |
| homeostatic | 9dpa | 71.29989855 | 34.84889452 | 53.07439654 | -1.036700311 |
| homeostatic | 9dpa | 61.48306996 | 47.9970755 | 54.74007273 | -0.356004867 |
| homeostatic | 9dpa | 495.2699758 | 461.0908886 | 478.1804322 | -0.099358914 |
| homeostatic | 9dpa | 66.00954429 | 46.80123109 | 56.40538769 | -0.489499795 |
| homeostatic | 9dpa | 60.21906254 | 12.83512474 | 36.52709364 | -2.234556893 |
| homeostatic | 9dpa | 81.09152712 | 55.42124038 | 68.25638375 | -0.555290093 |
| homeostatic | 9dpa | 18.11902263 | 43.28101703 | 30.70001983 | 1.25578437 |
| homeostatic | 9dpa | 135.2186826 | 99.62021362 | 117.4194481 | -0.438011069 |
| homeostatic | 9dpa | 1877.584844 | 2437.72247 | 2157.653657 | 0.376370504 |
| homeostatic | 9dpa | 71.70589778 | 52.04437448 | 61.87513613 | -0.455452824 |
| homeostatic | 9dpa | 142.5799876 | 105.068624 | 123.8243058 | -0.444372176 |
| homeostatic | 9dpa | 110.7941093 | 22.3842668 | 66.58918805 | -2.306012515 |
| homeostatic | 9dpa | 89.55877744 | 81.40818392 | 85.48348068 | -0.145467811 |
| homeostatic | 9dpa | 10.07331758 | 34.0563939 | 22.06485574 | 1.7593152 |
| homeostatic | 9dpa | 139.9929274 | 109.8074201 | 124.9001737 | -0.351378399 |
| homeostatic | 9dpa | 53.05794725 | 11.52069482 | 32.28932103 | -2.1975788 |
| homeostatic | 9dpa | 53.05794725 | 11.52069482 | 32.28932103 | -2.1975788 |
| homeostatic | 9dpa | 645.8955599 | 886.450546 | 766.1730529 | 0.456688657 |
| homeostatic | 9dpa | 417.7258165 | 442.6928529 | 430.2093347 | 0.086269757 |
| homeostatic | 9dpa | 7324.223512 | 5589.516576 | 6456.870044 | -0.390048405 |
| homeostatic | 9dpa | 118.3581968 | 140.068326 | 129.2132614 | 0.250759563 |
| homeostatic | 9dpa | 29.17381292 | 76.5352583 | 52.85453561 | 1.390537899 |
| homeostatic | 9dpa | 4092.708252 | 4397.920916 | 4245.314584 | 0.103800515 |
| homeostatic | 9dpa | 204.2363926 | 234.0762129 | 219.1563028 | 0.196728751 |
| homeostatic | 9dpa | 109.17241 | 124.1309952 | 116.6517026 | 0.186911651 |
| homeostatic | 9dpa | 3494.9337 | 6978.357128 | 5236.645414 | 0.997642795 |
| homeostatic | 9dpa | 97.95315823 | 123.856772 | 110.9049651 | 0.343922677 |
| homeostatic | 9dpa | 43907.04285 | 48716.72566 | 46311.88426 | 0.149975684 |
| homeostatic | 9dpa | 172.3768615 | 131.818092 | 152.0974767 | -0.386839813 |
| homeostatic | 9dpa | 166.8951672 | 186.9315327 | 176.91335 | 0.155520995 |
| homeostatic | 9dpa | 52.12093715 | 40.77098401 | 46.44596058 | -0.364705041 |
| homeostatic | 9dpa | 30.91161988 | 36.24331575 | 33.57746781 | 0.236190954 |
| homeostatic | 9dpa | 148.265853 | 125.8485541 | 137.0572036 | -0.238969722 |
| homeostatic | 9dpa | 142.6243563 | 168.2476902 | 155.4360233 | 0.240771541 |
| homeostatic | 9dpa | 371.5067418 | 335.5084331 | 353.5075874 | -0.14939042 |
| homeostatic | 9dpa | 42.55692344 | 6.010797295 | 24.28386037 | -2.817069219 |
| homeostatic | 9dpa | 68.04003816 | 41.69507915 | 54.86755866 | -0.70803692 |
| homeostatic | 9dpa | 57.4262903 | 42.0209747 | 49.7236325 | -0.455786139 |
| homeostatic | 9dpa | 373.6384206 | 417.6493377 | 395.6438792 | 0.158812842 |
| homeostatic | 9dpa | 12.78463976 | 43.33678277 | 28.06071127 | 1.762659966 |
| homeostatic | 9dpa | 12528.52442 | 13386.61555 | 12957.56998 | 0.095781855 |

| | | | | | |
|---|---|---|---|---|---|
| homeostatic | 9dpa | 36646.0478 | 40852.10843 | 38749.07812 | 0.156753616 |
| homeostatic | 9dpa | 31.86865934 | 21.40347853 | 26.63606894 | -0.56456598 |
| homeostatic | 9dpa | 17.91579108 | 25.08810915 | 21.50195011 | 0.496426559 |
| homeostatic | 9dpa | 355.7184337 | 401.3415377 | 378.5299857 | 0.17775617 |
| homeostatic | 9dpa | 1264.180583 | 1088.483435 | 1176.332009 | -0.215118229 |
| homeostatic | 9dpa | 568.7152672 | 420.1473187 | 494.431293 | -0.435981099 |
| homeostatic | 9dpa | 147.6620286 | 114.3748352 | 131.0184319 | -0.36682593 |
| homeostatic | 9dpa | 318.8412098 | 240.2281814 | 279.5346956 | -0.410117124 |
| homeostatic | 9dpa | 45.63079798 | 37.02816095 | 41.32947946 | -0.32067102 |
| homeostatic | 9dpa | 105.1162517 | 76.95826831 | 91.03726 | -0.450983808 |
| homeostatic | 9dpa | 1002.631289 | 955.6069122 | 979.1191007 | -0.070924505 |
| homeostatic | 9dpa | 40.11192256 | 5.676864112 | 22.89439334 | -2.813385448 |
| homeostatic | 9dpa | 35.22019211 | 44.25479039 | 39.73749125 | 0.336978416 |
| homeostatic | 9dpa | 447.7378552 | 559.8292308 | 503.783543 | 0.322210107 |
| homeostatic | 9dpa | 29.25072086 | 36.75407153 | 33.0023962 | 0.340615267 |
| homeostatic | 9dpa | 623.0230573 | 529.6962677 | 576.3596625 | -0.234571183 |
| homeostatic | 9dpa | 81.8447757 | 154.099401 | 117.9720884 | 0.913347994 |
| homeostatic | 9dpa | 84.4096673 | 64.78731376 | 74.59849053 | -0.379591852 |
| homeostatic | 9dpa | 164.3332437 | 202.6317855 | 183.4825146 | 0.300194452 |
| homeostatic | 9dpa | 19.84392739 | 66.78182992 | 43.31287865 | 1.748362288 |
| homeostatic | 9dpa | 38.35479867 | 104.5310993 | 71.44294897 | 1.447085243 |
| homeostatic | 9dpa | 49.90048695 | 27.02080977 | 38.46064836 | -0.880777667 |
| homeostatic | 9dpa | 35.14239626 | 67.18897861 | 51.16568743 | 0.931599704 |
| homeostatic | 9dpa | 92.03145463 | 110.8491051 | 101.4402799 | 0.263242689 |
| homeostatic | 9dpa | 220.6916773 | 236.5320473 | 228.6118623 | 0.093848545 |
| homeostatic | 9dpa | 6.983152451 | 23.33037922 | 15.15676583 | 1.743643496 |
| homeostatic | 9dpa | 27.66128648 | 8.369677115 | 18.01548179 | -1.719006764 |
| homeostatic | 9dpa | 32.48976563 | 112.7866002 | 72.63818294 | 1.795582248 |
| homeostatic | 9dpa | 604.0536071 | 648.8971252 | 626.4753661 | 0.103480265 |
| homeostatic | 9dpa | 1562.85642 | 1482.812762 | 1522.834591 | -0.073653466 |
| homeostatic | 9dpa | 41.92556004 | 47.49159556 | 44.7085778 | 0.184270767 |
| homeostatic | 9dpa | 128.8437066 | 67.79588364 | 98.31979512 | -0.924902144 |
| homeostatic | 9dpa | 47.40822424 | 59.33095931 | 53.36959177 | 0.324388415 |
| homeostatic | 9dpa | 52.07699256 | 28.16852715 | 40.12275985 | -0.879223781 |
| homeostatic | 9dpa | 8796.269651 | 9820.692837 | 9308.481244 | 0.159122286 |
| homeostatic | 9dpa | 475.1953221 | 445.2060107 | 460.2006664 | -0.090003605 |
| homeostatic | 9dpa | 197.8684568 | 212.2247959 | 205.0466263 | 0.097731126 |
| homeostatic | 9dpa | 17.51403461 | 57.74727875 | 37.63065668 | 1.722307866 |
| homeostatic | 9dpa | 1120.249768 | 1178.020289 | 1149.135028 | 0.074085297 |
| homeostatic | 9dpa | 282.814761 | 303.9721556 | 293.3934583 | 0.100842073 |
| homeostatic | 9dpa | 23.67698218 | 4.889571329 | 14.28327675 | -2.287419115 |
| homeostatic | 9dpa | 758.2515792 | 873.3113517 | 815.7814654 | 0.203401066 |
| homeostatic | 9dpa | 88.56107258 | 59.29094583 | 73.92600921 | -0.577386866 |
| homeostatic | 9dpa | 47.28616923 | 18.12231789 | 32.70424356 | -1.384701343 |
| homeostatic | 9dpa | 58.05905659 | 21.81517925 | 39.93711792 | -1.414481426 |

| | | | | | |
|---|---|---|---|---|---|
| homeostatic | 9dpa | 101.9050498 | 70.0997569 | 86.00240333 | -0.540924036 |
| homeostatic | 9dpa | 52.64492195 | 41.11668001 | 46.88080098 | -0.364158906 |
| homeostatic | 9dpa | 107.7390743 | 30.96941721 | 69.35424574 | -1.800487133 |
| homeostatic | 9dpa | 30.29311316 | 25.65872683 | 27.97591999 | -0.242223977 |
| homeostatic | 9dpa | 29.76007267 | 83.21668107 | 56.48837687 | 1.485244552 |
| homeostatic | 9dpa | 38.57412906 | 15.34069258 | 26.95741082 | -1.333257758 |
| homeostatic | 9dpa | 698.4891564 | 736.2548045 | 717.3719805 | 0.080294778 |
| homeostatic | 9dpa | 50.75717992 | 56.66066778 | 53.70892385 | 0.16686381 |
| homeostatic | 9dpa | 309.157437 | 330.8682773 | 320.0128571 | 0.099929179 |
| homeostatic | 9dpa | 1909.048746 | 2117.87883 | 2013.463788 | 0.150673449 |
| homeostatic | 9dpa | 7.794937386 | 36.16090456 | 21.97792097 | 2.213511532 |
| homeostatic | 9dpa | 31.19022556 | 26.04544462 | 28.61783509 | -0.268052639 |
| homeostatic | 9dpa | 35.24731648 | 5.008997746 | 20.12815711 | -2.806985906 |
| homeostatic | 9dpa | 1255.249532 | 1380.725142 | 1317.987337 | 0.138167771 |
| homeostatic | 9dpa | 880.1054927 | 804.4059577 | 842.2557252 | -0.128588017 |
| homeostatic | 9dpa | 104.6182705 | 89.69991497 | 97.15909271 | -0.217321651 |
| homeostatic | 9dpa | 73.67912281 | 136.2852855 | 104.9822041 | 0.888370815 |
| homeostatic | 9dpa | 24.03193245 | 33.78432644 | 28.90812945 | 0.49199354 |
| homeostatic | 9dpa | 12.40245462 | 86.29161337 | 49.347034 | 2.797353986 |
| homeostatic | 9dpa | 989.803903 | 741.1331882 | 865.4685456 | -0.417740215 |
| homeostatic | 9dpa | 54.05903769 | 45.79684969 | 49.92794369 | -0.245440342 |
| homeostatic | 9dpa | 4697.405773 | 4467.593486 | 4582.49963 | -0.073012134 |
| homeostatic | 9dpa | 19.30040082 | 39.18098439 | 29.2406926 | 1.021246552 |
| homeostatic | 9dpa | 523.3178714 | 590.9694482 | 557.1436598 | 0.17572724 |
| homeostatic | 9dpa | 47.93260511 | 94.90589816 | 71.41925163 | 0.983974154 |
| homeostatic | 9dpa | 3.616778167 | 25.36507108 | 14.49092462 | 2.812033148 |
| homeostatic | 9dpa | 29.16870561 | 36.72980012 | 32.94925287 | 0.343161613 |
| homeostatic | 9dpa | 1686.995098 | 1245.060056 | 1466.027577 | -0.438639643 |
| homeostatic | 9dpa | 68.49917433 | 54.19007127 | 61.3446228 | -0.344864104 |
| homeostatic | 9dpa | 27.13571896 | 18.1768332 | 22.65627608 | -0.582946502 |
| homeostatic | 9dpa | 8.314599878 | 38.54657875 | 23.43058931 | 2.213511491 |
| homeostatic | 9dpa | 30.50446545 | 21.64686869 | 26.07566707 | -0.502997641 |
| homeostatic | 9dpa | 636.1797851 | 730.2787784 | 683.2292817 | 0.1981418 |
| homeostatic | 9dpa | 63.84647224 | 33.19118207 | 48.51882716 | -0.94505503 |
| homeostatic | 9dpa | 39.91046602 | 53.29079656 | 46.60063129 | 0.419443852 |
| homeostatic | 9dpa | 50.87794256 | 129.7525795 | 90.31526103 | 1.351136912 |
| homeostatic | 9dpa | 68.88808571 | 57.76832879 | 63.32820725 | -0.241720829 |
| homeostatic | 9dpa | 71.93930276 | 115.6088504 | 93.77407659 | 0.686429576 |
| homeostatic | 9dpa | 48.99142502 | 7.012596844 | 28.00201093 | -2.798374296 |
| homeostatic | 9dpa | 299.3212067 | 271.65164 | 285.4864233 | -0.14074632 |
| homeostatic | 9dpa | 20.11076782 | 31.53439253 | 25.82258017 | 0.635840832 |
| homeostatic | 9dpa | 197.7301714 | 179.9102531 | 188.8202122 | -0.138578224 |
| homeostatic | 9dpa | 36.25587983 | 14.49687993 | 25.37637988 | -1.321846421 |
| homeostatic | 9dpa | 28.8434614 | 18.97410762 | 23.90878451 | -0.603273751 |
| homeostatic | 9dpa | 233.0957721 | 200.2650924 | 216.6804322 | -0.22234889 |

| | | | | | |
|---|---|---|---|---|---|
| homeostatic | 9dpa | 64.00805111 | 90.02944604 | 77.01874858 | 0.494975841 |
| homeostatic | 9dpa | 8.568968645 | 40.06558146 | 24.31727505 | 2.220641415 |
| homeostatic | 9dpa | 976.1134585 | 1046.360144 | 1011.236801 | 0.101673683 |
| homeostatic | 9dpa | 31.30630936 | 46.2730513 | 38.78968033 | 0.552308186 |
| homeostatic | 9dpa | 54.66282534 | 11.33958955 | 33.00120744 | -2.268889137 |
| homeostatic | 9dpa | 142.5052344 | 115.3613256 | 128.93328 | -0.303751332 |
| homeostatic | 9dpa | 26.70189912 | 51.25538989 | 38.97864451 | 0.935126936 |
| homeostatic | 9dpa | 5.924484446 | 29.43924058 | 17.68186251 | 2.311817359 |
| homeostatic | 9dpa | 344.4264803 | 283.8892208 | 314.1578505 | -0.278019718 |
| homeostatic | 9dpa | 9937.811176 | 9284.410337 | 9611.110757 | -0.098062884 |
| homeostatic | 9dpa | 105.2812177 | 124.5682448 | 114.9247313 | 0.250149984 |
| homeostatic | 9dpa | 92.78084511 | 105.0557827 | 98.91831392 | 0.174125609 |
| homeostatic | 9dpa | 240.474025 | 296.9232255 | 268.6986253 | 0.303380327 |
| homeostatic | 9dpa | 15.32062953 | 38.46853284 | 26.89458118 | 1.32723463 |
| homeostatic | 9dpa | 73.84145477 | 61.24027532 | 67.54086504 | -0.258009874 |
| homeostatic | 9dpa | 53.22961944 | 39.83904593 | 46.53433268 | -0.413094738 |
| homeostatic | 9dpa | 41.42201724 | 78.09522835 | 59.75862279 | 0.912571051 |
| homeostatic | 9dpa | 221.7522438 | 318.2738844 | 270.0130641 | 0.520788849 |
| homeostatic | 9dpa | 87.47756858 | 101.3307499 | 94.40415922 | 0.202318228 |
| homeostatic | 9dpa | 590.8564054 | 632.2785311 | 611.5674682 | 0.10049704 |
| homeostatic | 9dpa | 7.508825942 | 24.67830041 | 16.09356318 | 1.714154189 |
| homeostatic | 9dpa | 96.12509553 | 84.15988899 | 90.14249226 | -0.192703996 |
| homeostatic | 9dpa | 87.8620544 | 135.6818731 | 111.7719637 | 0.628981658 |
| homeostatic | 9dpa | 67.21808595 | 19.60201864 | 43.4100523 | -1.778569751 |
| homeostatic | 9dpa | 37.15116655 | 46.56227399 | 41.85672027 | 0.325026947 |
| homeostatic | 9dpa | 409.6483458 | 372.3148392 | 390.9815925 | -0.138259822 |
| homeostatic | 9dpa | 36.41121616 | 29.13919559 | 32.77520587 | -0.315772656 |
| homeostatic | 9dpa | 171.6599312 | 134.215946 | 152.9379386 | -0.355400718 |
| homeostatic | 9dpa | 335.2705461 | 252.6581309 | 293.9643385 | -0.409990953 |
| homeostatic | 9dpa | 7.666971945 | 35.91440295 | 21.79068745 | 2.222815308 |
| homeostatic | 9dpa | 55.689705 | 33.44164016 | 44.56567258 | -0.730945202 |
| homeostatic | 9dpa | 198.7128629 | 103.1730465 | 150.9429547 | -0.946480524 |
| homeostatic | 9dpa | 193.2031725 | 144.6225214 | 168.9128469 | -0.415080553 |
| homeostatic | 9dpa | 63.53163162 | 18.29748208 | 40.91455685 | -1.795340164 |
| homeostatic | 9dpa | 44.16759466 | 28.92666453 | 36.5471296 | -0.617616529 |
| homeostatic | 9dpa | 142.4265836 | 181.8572303 | 162.141907 | 0.352146424 |
| homeostatic | 9dpa | 29.58096752 | 101.75313 | 65.66704875 | 1.78134169 |
| homeostatic | 9dpa | 54.60056295 | 41.41785775 | 48.00921035 | -0.393283272 |
| homeostatic | 9dpa | 99.99262469 | 86.13774002 | 93.06518236 | -0.221708703 |
| homeostatic | 9dpa | 52.99867922 | 33.03019608 | 43.01443765 | -0.677487078 |
| homeostatic | 9dpa | 2187.937469 | 2003.917267 | 2095.927368 | -0.127417879 |
| homeostatic | 9dpa | 13297.79147 | 11603.94992 | 12450.8707 | -0.196437836 |
| homeostatic | 9dpa | 101.7658475 | 128.6114249 | 115.1886362 | 0.343039173 |
| homeostatic | 9dpa | 48.15751928 | 54.13725525 | 51.14738726 | 0.173043159 |
| homeostatic | 9dpa | 86.61324973 | 24.56911068 | 55.59118021 | -1.817796887 |

| | | | | | |
|---|---|---|---|---|---|
| homeostatic | 9dpa | 51.81288611 | 44.71959497 | 48.26624054 | -0.209635291 |
| homeostatic | 9dpa | 16.39702586 | 53.46951961 | 34.93327274 | 1.704617565 |
| homeostatic | 9dpa | 116.9314675 | 83.48665762 | 100.2090626 | -0.481501262 |
| homeostatic | 9dpa | 9.873587355 | 68.12385419 | 38.99872077 | 2.786849603 |
| homeostatic | 9dpa | 133.9221875 | 118.6339547 | 126.2780711 | -0.17478524 |
| homeostatic | 9dpa | 266.0048914 | 284.9295172 | 275.4672043 | 0.097779952 |
| homeostatic | 9dpa | 52.3998578 | 62.66144343 | 57.53065062 | 0.268963512 |
| homeostatic | 9dpa | 63.70495219 | 80.55036027 | 72.12765623 | 0.338039291 |
| homeostatic | 9dpa | 337.6536518 | 386.7952876 | 362.2244697 | 0.195141244 |
| homeostatic | 9dpa | 71.45108201 | 15.29348866 | 43.37228533 | -2.222325132 |
| homeostatic | 9dpa | 384.0108452 | 414.8632693 | 399.4370572 | 0.115656694 |
| homeostatic | 9dpa | 45.03824253 | 35.43653811 | 40.23739032 | -0.356026098 |
| homeostatic | 9dpa | 80.96799425 | 108.1980913 | 94.58304279 | 0.416366052 |
| homeostatic | 9dpa | 69.27605054 | 92.46737248 | 80.87171151 | 0.411318529 |
| homeostatic | 9dpa | 11.94272548 | 26.9661646 | 19.45444504 | 1.179303686 |
| homeostatic | 9dpa | 52.08419502 | 32.31441933 | 42.19930718 | -0.679311014 |
| homeostatic | 9dpa | 131.6181063 | 106.5223243 | 119.0702153 | -0.304885908 |
| homeostatic | 9dpa | 59.20149335 | 23.61816456 | 41.40982895 | -1.32060921 |
| homeostatic | 9dpa | 28.72081179 | 21.90628511 | 25.31354845 | -0.382849071 |
| homeostatic | 9dpa | 46.52751212 | 14.20832222 | 30.36791717 | -1.710985135 |
| homeostatic | 9dpa | 254.8051033 | 305.7891678 | 280.2971356 | 0.263574015 |
| homeostatic | 9dpa | 3305.290694 | 3620.530005 | 3462.910349 | 0.131976304 |
| homeostatic | 9dpa | 28.94102092 | 18.67176443 | 23.80639267 | -0.63261763 |
| homeostatic | 9dpa | 103.0422263 | 69.06293578 | 86.05258105 | -0.580966518 |
| homeostatic | 9dpa | 87.20911357 | 103.4982174 | 95.35366549 | 0.239915351 |
| homeostatic | 9dpa | 422.8392712 | 292.5450799 | 357.6921755 | -0.533235329 |
| homeostatic | 9dpa | 74.03125179 | 103.1532342 | 88.59224298 | 0.481192571 |
| homeostatic | 9dpa | 61.14604954 | 55.14737533 | 58.14671243 | -0.164496194 |
| homeostatic | 9dpa | 153.2980146 | 121.970101 | 137.6340578 | -0.332213357 |
| homeostatic | 9dpa | 32.25263391 | 64.86750046 | 48.56006719 | 1.00690604 |
| homeostatic | 9dpa | 222.558669 | 176.9486669 | 199.7536679 | -0.330368472 |
| homeostatic | 9dpa | 54.16489311 | 16.19670503 | 35.18079907 | -1.747551185 |
| homeostatic | 9dpa | 80.39044945 | 65.52486379 | 72.95765662 | -0.306444258 |
| homeostatic | 9dpa | 34.0969294 | 27.70951755 | 30.90322348 | -0.310077703 |
| homeostatic | 9dpa | 21.95904809 | 35.49190387 | 28.72547598 | 0.691438101 |
| homeostatic | 9dpa | 86.12898073 | 113.8693383 | 99.99915951 | 0.401546213 |
| homeostatic | 9dpa | 37.73826669 | 27.49557945 | 32.61692307 | -0.474069297 |
| homeostatic | 9dpa | 31.09992496 | 25.38984508 | 28.24488502 | -0.297975389 |
| homeostatic | 9dpa | 36.93404816 | 48.96570996 | 42.94987906 | 0.403816957 |
| homeostatic | 9dpa | 54.3330784 | 44.32420134 | 49.32863987 | -0.303399138 |
| homeostatic | 9dpa | 337.5763573 | 387.7487863 | 362.6625718 | 0.197002326 |
| homeostatic | 9dpa | 14466.27751 | 17698.01441 | 16082.14596 | 0.290877042 |
| homeostatic | 9dpa | 27.40752969 | 32.22889741 | 29.81821355 | 0.238556102 |
| homeostatic | 9dpa | 513.2910041 | 393.4753669 | 453.3831855 | -0.382532397 |
| homeostatic | 9dpa | 53.44372874 | 75.44562484 | 64.44467679 | 0.495655468 |

| | | | | | |
|---|---|---|---|---|---|
| homeostatic | 9dpa | 1016.230138 | 1079.186133 | 1047.708136 | 0.087854808 |
| homeostatic | 9dpa | 74.69822893 | 55.770234 | 65.23423147 | -0.427189275 |
| homeostatic | 9dpa | 5.564274103 | 38.31720494 | 21.94073952 | 2.7859715 |
| homeostatic | 9dpa | 36.30620008 | 27.95252168 | 32.12936088 | -0.383668345 |
| homeostatic | 9dpa | 38605.23485 | 34764.07433 | 36684.65459 | -0.151228176 |
| homeostatic | 9dpa | 13.22349925 | 35.97952187 | 24.60151056 | 1.442886603 |
| homeostatic | 9dpa | 28.92868619 | 21.28558335 | 25.10713477 | -0.457454243 |
| homeostatic | 9dpa | 42.24765293 | 56.06321825 | 49.15543559 | 0.396683614 |
| homeostatic | 9dpa | 156.7401413 | 57.55411534 | 107.1471283 | -1.445822241 |
| homeostatic | 9dpa | 11.88585703 | 23.87913984 | 17.88249843 | 0.997351596 |
| homeostatic | 9dpa | 421.5502156 | 380.6176518 | 401.0839337 | -0.142802502 |
| homeostatic | 9dpa | 22.19207453 | 30.30465182 | 26.24836317 | 0.449801316 |
| homeostatic | 9dpa | 15.02354008 | 102.7275674 | 58.87555376 | 2.774271147 |
| homeostatic | 9dpa | 46.07531154 | 6.678663661 | 26.3769876 | -2.779880207 |
| homeostatic | 9dpa | 62.57348489 | 18.89503123 | 40.73425806 | -1.730364517 |
| homeostatic | 9dpa | 121.7468359 | 65.5905775 | 93.6687067 | -0.891055748 |
| homeostatic | 9dpa | 38.83742966 | 79.44153173 | 59.13948069 | 1.029323644 |
| homeostatic | 9dpa | 12.21206857 | 56.13154059 | 34.17180458 | 2.200379693 |
| homeostatic | 9dpa | 56.77590689 | 27.50981252 | 42.14285971 | -1.044756739 |
| homeostatic | 9dpa | 27.96483937 | 4.060944273 | 16.01289182 | -2.785958873 |
| homeostatic | 9dpa | 60.38561959 | 24.64898955 | 42.51730457 | -1.290174034 |
| homeostatic | 9dpa | 48.2047947 | 93.2295135 | 70.7171541 | 0.954088704 |
| homeostatic | 9dpa | 23.94906561 | 44.83483333 | 34.39194947 | 0.902749601 |
| homeostatic | 9dpa | 56.23671256 | 8.181362985 | 32.20903777 | -2.775924858 |
| homeostatic | 9dpa | 169.7727636 | 212.4761846 | 191.1244741 | 0.326695502 |
| homeostatic | 9dpa | 75.07399208 | 67.42692187 | 71.25045698 | -0.156808976 |
| homeostatic | 9dpa | 1141.506171 | 1078.123855 | 1109.815013 | -0.07921003 |
| homeostatic | 9dpa | 26.63369937 | 5.669794773 | 16.15174707 | -2.230837373 |
| homeostatic | 9dpa | 20.62967021 | 52.4115613 | 36.52061575 | 1.344654309 |
| homeostatic | 9dpa | 636.3103711 | 707.9022795 | 672.1063253 | 0.156116702 |
| homeostatic | 9dpa | 149.0679303 | 81.48683118 | 115.2773808 | -0.870850741 |
| homeostatic | 9dpa | 76.00751705 | 66.8919664 | 71.44974173 | -0.182306163 |
| homeostatic | 9dpa | 10.39324985 | 33.77284469 | 22.08304727 | 1.699662988 |
| homeostatic | 9dpa | 646.4053402 | 698.5566505 | 672.4809954 | 0.111286152 |
| homeostatic | 9dpa | 489.7612332 | 451.2734459 | 470.5173395 | -0.12087232 |
| homeostatic | 9dpa | 14940.84698 | 16031.01946 | 15485.93322 | 0.101742168 |
| homeostatic | 9dpa | 11.41618927 | 29.67482423 | 20.54550675 | 1.37826864 |
| homeostatic | 9dpa | 165.5927949 | 134.3043668 | 149.9485808 | -0.299250444 |
| homeostatic | 9dpa | 214.1815519 | 177.3421027 | 195.7618273 | -0.26769944 |
| homeostatic | 9dpa | 72.46661709 | 108.9643041 | 90.71546059 | 0.585888963 |
| homeostatic | 9dpa | 10.37296204 | 70.90088188 | 40.63692196 | 2.770763173 |
| homeostatic | 9dpa | 21.16007104 | 27.83137785 | 24.49572444 | 0.398830532 |
| homeostatic | 9dpa | 65.04240354 | 33.29609836 | 49.16925095 | -0.969724882 |
| homeostatic | 9dpa | 146.2441057 | 111.1588868 | 128.7014962 | -0.394942474 |
| homeostatic | 9dpa | 108.2498121 | 68.3206732 | 88.28524264 | -0.659615337 |

| | | | | | |
|---|---|---|---|---|---|
| homeostatic | 9dpa | 368.8439665 | 304.0802983 | 336.4621324 | -0.27901534 |
| homeostatic | 9dpa | 30.85379233 | 41.34596655 | 36.09987944 | 0.431205259 |
| homeostatic | 9dpa | 206.6110406 | 174.3541772 | 190.4826089 | -0.242867741 |
| homeostatic | 9dpa | 1132.952486 | 1037.230473 | 1085.09148 | -0.127134584 |
| homeostatic | 9dpa | 144.6871628 | 199.4002996 | 172.0437312 | 0.464255464 |
| homeostatic | 9dpa | 76.93958069 | 63.31064539 | 70.12511304 | -0.280776537 |
| homeostatic | 9dpa | 90.30943797 | 58.31073412 | 74.31008604 | -0.634846726 |
| homeostatic | 9dpa | 221.9864062 | 199.5838359 | 210.7851211 | -0.156923795 |
| homeostatic | 9dpa | 77.47435498 | 31.21057958 | 54.34246728 | -1.308323497 |
| homeostatic | 9dpa | 22.70069466 | 31.02934982 | 26.86502224 | 0.452975313 |
| homeostatic | 9dpa | 44.56085737 | 9.685899405 | 27.12337839 | -2.201144902 |
| homeostatic | 9dpa | 44.00951583 | 27.75648158 | 35.8829987 | -0.654597112 |
| homeostatic | 9dpa | 251.7296199 | 233.079048 | 242.404334 | -0.118509137 |
| homeostatic | 9dpa | 89.96309757 | 177.8421107 | 133.9026042 | 0.983342721 |
| homeostatic | 9dpa | 69.76349667 | 60.36598719 | 65.06474193 | -0.196660328 |
| homeostatic | 9dpa | 862.6894755 | 931.7199448 | 897.2047102 | 0.110039385 |
| homeostatic | 9dpa | 122.3304936 | 174.5826361 | 148.4565649 | 0.512211043 |
| homeostatic | 9dpa | 124.9907629 | 115.4130871 | 120.201925 | -0.121174095 |
| homeostatic | 9dpa | 93.97066191 | 129.135055 | 111.5528584 | 0.456585269 |
| homeostatic | 9dpa | 99.99232203 | 80.66253165 | 90.32742684 | -0.305995158 |
| homeostatic | 9dpa | 149.4873139 | 198.2275876 | 173.8574508 | 0.40584167 |
| homeostatic | 9dpa | 400.6389912 | 490.9501414 | 445.7945663 | 0.292401489 |
| homeostatic | 9dpa | 66.02278376 | 58.15102885 | 62.08690631 | -0.1773778 |
| homeostatic | 9dpa | 36.02253261 | 13.93038242 | 24.97645751 | -1.371538805 |
| homeostatic | 9dpa | 69.97992477 | 95.54320367 | 82.76156422 | 0.44874516 |
| homeostatic | 9dpa | 281.4150917 | 355.6832351 | 318.5491634 | 0.336713625 |
| homeostatic | 9dpa | 13.28161133 | 26.97754027 | 20.1295758 | 1.013431158 |
| homeostatic | 9dpa | 68.73125592 | 51.36371705 | 60.04748649 | -0.426522805 |
| homeostatic | 9dpa | 268.6858393 | 183.9774679 | 226.3316536 | -0.54398925 |
| homeostatic | 9dpa | 70.49520656 | 54.39600386 | 62.44560521 | -0.372895261 |
| homeostatic | 9dpa | 83.16381947 | 38.12015142 | 60.64198545 | -1.122846554 |
| homeostatic | 9dpa | 32.57002542 | 24.34510222 | 28.45756382 | -0.419267166 |
| homeostatic | 9dpa | 137.8460836 | 53.72639756 | 95.7862406 | -1.359024839 |
| homeostatic | 9dpa | 19.4268739 | 35.00173796 | 27.21430593 | 0.845254752 |
| homeostatic | 9dpa | 45.75645274 | 67.27472023 | 56.51558649 | 0.558126898 |
| homeostatic | 9dpa | 66.52022155 | 43.64300554 | 55.08161354 | -0.609889236 |
| homeostatic | 9dpa | 17.39715503 | 35.521674 | 26.45941451 | 1.034559475 |
| homeostatic | 9dpa | 222.0292739 | 186.9463402 | 204.487807 | -0.247729053 |
| homeostatic | 9dpa | 768.7112962 | 846.1317445 | 807.4215203 | 0.138874827 |
| homeostatic | 9dpa | 39.20353673 | 51.44353668 | 45.32353671 | 0.388106896 |
| homeostatic | 9dpa | 19.44681926 | 50.12987419 | 34.78834672 | 1.367147087 |
| homeostatic | 9dpa | 690.8175307 | 738.4702402 | 714.6438854 | 0.094430516 |
| homeostatic | 9dpa | 194.1826817 | 143.6495451 | 168.9161134 | -0.434794059 |
| homeostatic | 9dpa | 55.50746649 | 36.65493086 | 46.08119867 | -0.592771783 |
| homeostatic | 9dpa | 408.4114666 | 349.8268792 | 379.1191729 | -0.222186253 |

| | | | | | |
|---|---|---|---|---|---|
| homeostatic | 9dpa | 105.1935487 | 70.91487995 | 88.0542143 | -0.567949964 |
| homeostatic | 9dpa | 510.9127518 | 476.7214252 | 493.8170885 | -0.102887532 |
| homeostatic | 9dpa | 77.68800778 | 41.85287276 | 59.77044027 | -0.890903154 |
| homeostatic | 9dpa | 53.05717991 | 67.59524503 | 60.32621247 | 0.349617358 |
| homeostatic | 9dpa | 1605.108664 | 1697.88946 | 1651.499062 | 0.082257256 |
| homeostatic | 9dpa | 35.62158287 | 44.77827528 | 40.19992908 | 0.339251477 |
| homeostatic | 9dpa | 299.9474817 | 322.0798692 | 311.0136754 | 0.093679517 |
| homeostatic | 9dpa | 92.38506637 | 78.42139479 | 85.40323058 | -0.240616732 |
| homeostatic | 9dpa | 28.60186837 | 36.96534817 | 32.78360827 | 0.359507225 |
| homeostatic | 9dpa | 14.97605366 | 71.45311188 | 43.21458277 | 2.255362037 |
| homeostatic | 9dpa | 47.38734346 | 14.61343084 | 31.00038715 | -1.693248075 |
| homeostatic | 9dpa | 267.3235662 | 206.1008883 | 236.7122272 | -0.374209296 |
| homeostatic | 9dpa | 476.430282 | 517.7185507 | 497.0744164 | 0.11941042 |
| homeostatic | 9dpa | 37.76415015 | 60.28954661 | 49.02684838 | 0.675798832 |
| homeostatic | 9dpa | 45.3766932 | 37.6146432 | 41.4956682 | -0.272393305 |
| homeostatic | 9dpa | 33.15299896 | 48.41951079 | 40.78625487 | 0.552634385 |
| homeostatic | 9dpa | 68.55304601 | 60.02488182 | 64.28896391 | -0.185668388 |
| homeostatic | 9dpa | 16.08963661 | 23.37045748 | 19.73004705 | 0.541420007 |
| homeostatic | 9dpa | 151.8940495 | 220.8057364 | 186.3498929 | 0.53949228 |
| homeostatic | 9dpa | 502.1333771 | 388.6978092 | 445.4155931 | -0.367817506 |
| homeostatic | 9dpa | 23.86477312 | 5.076180342 | 14.47047673 | -2.235322059 |
| homeostatic | 9dpa | 1257.485868 | 1122.410615 | 1189.948242 | -0.164025845 |
| homeostatic | 9dpa | 133.8884667 | 161.6852945 | 147.7868806 | 0.266553912 |
| homeostatic | 9dpa | 51.47735376 | 36.84981033 | 44.16358204 | -0.472509505 |
| homeostatic | 9dpa | 24.85959959 | 39.63806877 | 32.24883418 | 0.671711908 |
| homeostatic | 9dpa | 96.90080694 | 37.91819255 | 67.40949975 | -1.351956968 |
| homeostatic | 9dpa | 178.4470722 | 148.7727106 | 163.6098914 | -0.257273425 |
| homeostatic | 9dpa | 49.11880397 | 25.86685806 | 37.49283102 | -0.924774363 |
| homeostatic | 9dpa | 11.15167467 | 30.15988249 | 20.65577858 | 1.439230107 |
| homeostatic | 9dpa | 168.2081519 | 147.7523249 | 157.9802384 | -0.1921823 |
| homeostatic | 9dpa | 43.02491822 | 84.14221687 | 63.58356755 | 0.965544818 |
| homeostatic | 9dpa | 67.42340376 | 74.84277471 | 71.13308924 | 0.155163311 |
| homeostatic | 9dpa | 39.60957364 | 51.48858484 | 45.54907924 | 0.379042345 |
| homeostatic | 9dpa | 143.3783495 | 69.36290893 | 106.3706292 | -1.047922034 |
| homeostatic | 9dpa | 272.3116426 | 88.41269369 | 180.3621682 | -1.622265188 |
| homeostatic | 9dpa | 29.91699959 | 21.20630339 | 25.56165149 | -0.509470928 |
| homeostatic | 9dpa | 356.9898442 | 373.4476659 | 365.2187551 | 0.06699041 |
| homeostatic | 9dpa | 36.7060021 | 50.81633095 | 43.76116653 | 0.462401147 |
| homeostatic | 9dpa | 9.706701443 | 65.43481472 | 37.57075808 | 2.753515626 |
| homeostatic | 9dpa | 1991.938763 | 1814.825835 | 1903.382299 | -0.135114722 |
| homeostatic | 9dpa | 31.49538726 | 16.04133816 | 23.76836271 | -0.973457445 |
| homeostatic | 9dpa | 68.33680484 | 10.15236068 | 39.24458276 | -2.751434475 |
| homeostatic | 9dpa | 268.5442271 | 235.4969478 | 252.0205875 | -0.189856701 |
| homeostatic | 9dpa | 31.84038225 | 38.63563606 | 35.23800915 | 0.289526887 |
| homeostatic | 9dpa | 425.9444632 | 297.7333026 | 361.8388829 | -0.515818724 |

| | | | | | |
|---|---|---|---|---|---|
| homeostatic | 9dpa | 43.65557582 | 33.93945454 | 38.79751518 | -0.380499183 |
| homeostatic | 9dpa | 127.0616617 | 110.3217818 | 118.6917218 | -0.204720271 |
| homeostatic | 9dpa | 194.958848 | 170.1561587 | 182.5575033 | -0.196567878 |
| homeostatic | 9dpa | 1754.305233 | 1963.456965 | 1858.881099 | 0.163330556 |
| homeostatic | 9dpa | 33.7692537 | 112.2946423 | 73.031948 | 1.733383916 |
| homeostatic | 9dpa | 522.3946809 | 542.2538656 | 532.3242733 | 0.053434786 |
| homeostatic | 9dpa | 94.76524585 | 77.42792523 | 86.09658554 | -0.284730715 |
| homeostatic | 9dpa | 76.00435206 | 50.77027972 | 63.38731589 | -0.581585004 |
| homeostatic | 9dpa | 221.3160685 | 118.8371813 | 170.0766249 | -0.897062824 |
| homeostatic | 9dpa | 13.86671635 | 93.11142746 | 53.4890719 | 2.747813393 |
| homeostatic | 9dpa | 195.5846135 | 77.41226957 | 136.4984416 | -1.335511883 |
| homeostatic | 9dpa | 76.66049615 | 64.15157716 | 70.40603665 | -0.249226668 |
| homeostatic | 9dpa | 236.4689883 | 194.3175983 | 215.3932933 | -0.285132481 |
| homeostatic | 9dpa | 42.07677846 | 57.23753548 | 49.65715697 | 0.442248407 |
| homeostatic | 9dpa | 130.1067547 | 95.78062822 | 112.9436915 | -0.439314794 |
| homeostatic | 9dpa | 391.5616148 | 438.6808528 | 415.1212338 | 0.164405759 |
| homeostatic | 9dpa | 33.52937934 | 51.49076295 | 42.51007114 | 0.622424767 |
| homeostatic | 9dpa | 949.7993155 | 1008.839833 | 979.3195743 | 0.089688909 |
| homeostatic | 9dpa | 63.93505354 | 77.15497881 | 70.54501617 | 0.265264655 |
| homeostatic | 9dpa | 74.95527015 | 84.14049622 | 79.54788318 | 0.161856093 |
| homeostatic | 9dpa | 61.90623522 | 25.13275403 | 43.51949463 | -1.300100284 |
| homeostatic | 9dpa | 518.8833087 | 373.7790806 | 446.3311946 | -0.471759293 |
| homeostatic | 9dpa | 848.098742 | 895.3026233 | 871.7006827 | 0.07890124 |
| homeostatic | 9dpa | 101.271339 | 92.78150338 | 97.02642118 | -0.140526911 |
| homeostatic | 9dpa | 385.7406263 | 333.3729908 | 359.5568085 | -0.212277215 |
| homeostatic | 9dpa | 648.6252974 | 721.2885328 | 684.9569151 | 0.153273654 |
| homeostatic | 9dpa | 86.39188758 | 97.48183871 | 91.93686315 | 0.172268933 |
| homeostatic | 9dpa | 77.06407129 | 150.0007042 | 113.5323877 | 0.960277603 |
| homeostatic | 9dpa | 33.08311928 | 10.16530225 | 21.62421077 | -1.697177707 |
| homeostatic | 9dpa | 816.137845 | 749.4263322 | 782.7820886 | -0.124617444 |
| homeostatic | 9dpa | 197.7343971 | 171.0683496 | 184.4013734 | -0.206894235 |
| homeostatic | 9dpa | 59.80395414 | 52.00859785 | 55.90627599 | -0.210907492 |
| homeostatic | 9dpa | 29.12253105 | 40.38035158 | 34.75144131 | 0.472722856 |
| homeostatic | 9dpa | 45.88091403 | 24.85726111 | 35.36908757 | -0.880002698 |
| homeostatic | 9dpa | 96.11257053 | 149.0725792 | 122.5925748 | 0.631188867 |
| homeostatic | 9dpa | 13.6907112 | 27.29596208 | 20.49333664 | 0.985421908 |
| homeostatic | 9dpa | 48.46995673 | 10.85282845 | 29.66139259 | -2.152794452 |
| homeostatic | 9dpa | 1934.563219 | 2146.151802 | 2040.357511 | 0.150760683 |
| homeostatic | 9dpa | 112.7731617 | 91.05238837 | 101.912775 | -0.303665301 |
| homeostatic | 9dpa | 77.11762059 | 51.26466581 | 64.1911432 | -0.584612029 |
| homeostatic | 9dpa | 35.07123516 | 5.175964338 | 20.12359975 | -2.752259154 |
| homeostatic | 9dpa | 4531.474486 | 4856.73591 | 4694.105198 | 0.100285622 |
| homeostatic | 9dpa | 8.79446782 | 39.86875983 | 24.33161382 | 2.17653676 |
| homeostatic | 9dpa | 181.992463 | 160.6598445 | 171.3261537 | -0.174929248 |
| homeostatic | 9dpa | 61.97738037 | 51.06266364 | 56.52002201 | -0.281701381 |

| | | | | | |
|---|---|---|---|---|---|
| homeostatic | 9dpa | 58.51194415 | 100.4346912 | 79.47331766 | 0.777664963 |
| homeostatic | 9dpa | 265.6324443 | 224.4192461 | 245.0258452 | -0.240347326 |
| homeostatic | 9dpa | 76.59038986 | 37.42792258 | 57.00915622 | -1.032520949 |
| homeostatic | 9dpa | 177.5319265 | 136.489598 | 157.0107622 | -0.383167344 |
| homeostatic | 9dpa | 162.9151506 | 105.9834811 | 134.4493159 | -0.622332503 |
| homeostatic | 9dpa | 155.1426754 | 23.20835622 | 89.17551581 | -2.739009085 |
| homeostatic | 9dpa | 66.06091788 | 59.58207786 | 62.82149787 | -0.151797457 |
| homeostatic | 9dpa | 135.2628694 | 152.9932024 | 144.1280359 | 0.17707111 |
| homeostatic | 9dpa | 72.19565135 | 65.41868984 | 68.80717059 | -0.15395183 |
| homeostatic | 9dpa | 27.86276451 | 50.25197012 | 39.05736731 | 0.851033883 |
| homeostatic | 9dpa | 1186.687204 | 1360.984466 | 1273.835835 | 0.197112047 |
| homeostatic | 9dpa | 302.3750276 | 348.4317471 | 325.4033873 | 0.202395764 |
| homeostatic | 9dpa | 288.8545067 | 443.9830738 | 366.4187902 | 0.619965085 |
| homeostatic | 9dpa | 35.44404238 | 67.30848914 | 51.37626576 | 0.926731854 |
| homeostatic | 9dpa | 249.2718683 | 303.1344667 | 276.2031675 | 0.280858302 |
| homeostatic | 9dpa | 22.26121665 | 56.3304256 | 39.29582112 | 1.335387368 |
| homeostatic | 9dpa | 35.35244942 | 44.3396564 | 39.84605291 | 0.332434625 |
| homeostatic | 9dpa | 252.6776193 | 193.9898199 | 223.3337196 | -0.382011173 |
| homeostatic | 9dpa | 75.82092598 | 16.50230324 | 46.16161461 | -2.203338886 |
| homeostatic | 9dpa | 443.7906719 | 521.7583533 | 482.7745126 | 0.233499012 |
| homeostatic | 9dpa | 48.58659511 | 24.70265484 | 36.64462498 | -0.981732752 |
| homeostatic | 9dpa | 46.67911285 | 63.22206549 | 54.95058917 | 0.433171178 |
| homeostatic | 9dpa | 14.3165751 | 30.44236527 | 22.37947019 | 1.08782386 |
| homeostatic | 9dpa | 57.71863769 | 69.76595711 | 63.7422974 | 0.269286261 |
| homeostatic | 9dpa | 66.04300256 | 9.8510289 | 37.94701573 | -2.740748683 |
| homeostatic | 9dpa | 26.05924144 | 38.98239244 | 32.52081694 | 0.57494118 |
| homeostatic | 9dpa | 27.20393049 | 34.8350066 | 31.01946854 | 0.348679132 |
| homeostatic | 9dpa | 37.05154844 | 55.64008119 | 46.34581481 | 0.587863117 |
| homeostatic | 9dpa | 18.26543316 | 58.99064043 | 38.6280368 | 1.68792014 |
| homeostatic | 9dpa | 85.66159233 | 109.7702668 | 97.71592957 | 0.359984874 |
| homeostatic | 9dpa | 75.38893832 | 64.09395975 | 69.74144904 | -0.241083623 |
| homeostatic | 9dpa | 151.7531533 | 120.6920113 | 136.2225823 | -0.329603186 |
| homeostatic | 9dpa | 30.57410682 | 38.73583098 | 34.6549689 | 0.337507837 |
| homeostatic | 9dpa | 66.18703467 | 87.20755408 | 76.69729438 | 0.397812667 |
| homeostatic | 9dpa | 148.1210877 | 213.1544865 | 180.6377871 | 0.525334291 |
| homeostatic | 9dpa | 560.5109177 | 506.8748742 | 533.692896 | -0.140814114 |
| homeostatic | 9dpa | 321.8902547 | 279.4814412 | 300.685848 | -0.203517062 |
| homeostatic | 9dpa | 186.0794683 | 165.4612734 | 175.7703709 | -0.164782226 |
| homeostatic | 9dpa | 68.37391903 | 75.88550367 | 72.12971135 | 0.159407408 |
| homeostatic | 9dpa | 26.7259822 | 20.5515124 | 23.6387473 | -0.393860524 |
| homeostatic | 9dpa | 170.0432893 | 184.3196852 | 177.1814873 | 0.121311503 |
| homeostatic | 9dpa | 80.78418868 | 122.5760127 | 101.6801007 | 0.599443748 |
| homeostatic | 9dpa | 1594.507512 | 1469.385853 | 1531.946682 | -0.117958231 |
| homeostatic | 9dpa | 176.9231971 | 27.04858783 | 101.9858925 | -2.707924163 |
| homeostatic | 9dpa | 2547.478318 | 2795.864281 | 2671.6713 | 0.134063961 |

| | | | | | |
|---|---|---|---|---|---|
| homeostatic | 9dpa | 20.45254183 | 3.005398648 | 11.72897024 | -2.753475596 |
| homeostatic | 9dpa | 59.85289771 | 24.66018924 | 42.25654347 | -1.278935226 |
| homeostatic | 9dpa | 227.4338929 | 185.7096334 | 206.5717632 | -0.291135978 |
| homeostatic | 9dpa | 15.21487196 | 38.17931992 | 26.69709594 | 1.328249523 |
| homeostatic | 9dpa | 172.0303993 | 194.7241885 | 183.3772939 | 0.172312312 |
| homeostatic | 9dpa | 308.8249754 | 331.4443493 | 320.1346624 | 0.102532245 |
| homeostatic | 9dpa | 70.41188412 | 94.54859084 | 82.48023748 | 0.424557969 |
| homeostatic | 9dpa | 282.1007843 | 300.6462964 | 291.3735404 | 0.092181362 |
| homeostatic | 9dpa | 71.20961231 | 57.78877723 | 64.49919477 | -0.297035015 |
| homeostatic | 9dpa | 24.15071213 | 9.589518099 | 16.87011512 | -1.334843698 |
| homeostatic | 9dpa | 154.9855025 | 140.5661518 | 147.7758271 | -0.132624439 |
| homeostatic | 9dpa | 175.7800287 | 196.328261 | 186.0541449 | 0.167204135 |
| homeostatic | 9dpa | 81.43186236 | 104.5869962 | 93.00942927 | 0.36245897 |
| homeostatic | 9dpa | 13.21975349 | 35.43440114 | 24.32707731 | 1.4203693 |
| homeostatic | 9dpa | 41.71462927 | 28.66225403 | 35.18844165 | -0.539120493 |
| homeostatic | 9dpa | 370.7522844 | 315.45407 | 343.1031772 | -0.231302613 |
| homeostatic | 9dpa | 29.38826361 | 57.9685533 | 43.67840846 | 0.97873786 |
| homeostatic | 9dpa | 1028.325154 | 971.4068918 | 999.8660228 | -0.081704813 |
| homeostatic | 9dpa | 16.33979228 | 39.63297443 | 27.98638335 | 1.278889892 |
| homeostatic | 9dpa | 208.1143112 | 223.0271383 | 215.5707247 | 0.092399791 |
| homeostatic | 9dpa | 28.13627295 | 33.22300817 | 30.67964056 | 0.231953936 |
| homeostatic | 9dpa | 42.8474106 | 30.14464707 | 36.49602883 | -0.51092275 |
| homeostatic | 9dpa | 9.784551339 | 23.40552331 | 16.59503733 | 1.263071542 |
| homeostatic | 9dpa | 250.6072245 | 170.7273831 | 210.6673038 | -0.551846636 |
| homeostatic | 9dpa | 146.544068 | 181.6620053 | 164.1030366 | 0.3074598 |
| homeostatic | 9dpa | 171.2273426 | 192.0206809 | 181.6240118 | 0.171084704 |
| homeostatic | 9dpa | 5237.359072 | 5483.382701 | 5360.370887 | 0.06613586 |
| homeostatic | 9dpa | 55.73934503 | 8.348329577 | 32.04383731 | -2.734159469 |
| homeostatic | 9dpa | 44.38265711 | 9.644742649 | 27.01369988 | -2.203523385 |
| homeostatic | 9dpa | 210.4650645 | 183.1982345 | 196.8316495 | -0.200442787 |
| homeostatic | 9dpa | 35.03109214 | 49.18482066 | 42.1079564 | 0.489650283 |
| homeostatic | 9dpa | 45.96404968 | 14.41779772 | 30.1909237 | -1.669527857 |
| homeostatic | 9dpa | 129.2431518 | 111.8163254 | 120.5297386 | -0.220329639 |
| homeostatic | 9dpa | 275.9479343 | 261.8977599 | 268.9228471 | -0.078384005 |
| homeostatic | 9dpa | 136.2210427 | 151.9041235 | 144.0625831 | 0.154764279 |
| homeostatic | 9dpa | 49.31887801 | 35.76214865 | 42.54051333 | -0.469469352 |
| homeostatic | 9dpa | 52.90439577 | 34.41656809 | 43.66048193 | -0.621618785 |
| homeostatic | 9dpa | 62.57884775 | 18.89503123 | 40.73693949 | -1.730368853 |
| homeostatic | 9dpa | 95.54709343 | 57.95492096 | 76.7510072 | -0.720254022 |
| homeostatic | 9dpa | 106.9405377 | 92.33611504 | 99.63832635 | -0.2084724 |
| homeostatic | 9dpa | 106.9405377 | 92.33611504 | 99.63832635 | -0.2084724 |
| homeostatic | 9dpa | 106.9405377 | 92.33611504 | 99.63832635 | -0.2084724 |
| homeostatic | 9dpa | 106.9405377 | 92.33611504 | 99.63832635 | -0.2084724 |
| homeostatic | 9dpa | 57.84220011 | 17.77663999 | 37.80942005 | -1.697483126 |
| homeostatic | 9dpa | 464.1921359 | 419.9777773 | 442.0849566 | -0.143424706 |

| | | | | | |
|---|---|---|---|---|---|
| homeostatic | 9dpa | 278.1690867 | 308.5284317 | 293.3487592 | 0.145947939 |
| homeostatic | 9dpa | 128.9697918 | 152.3991634 | 140.6844776 | 0.248496904 |
| homeostatic | 9dpa | 30.64040358 | 58.15006439 | 44.39523398 | 0.92093719 |
| homeostatic | 9dpa | 3638.180046 | 4203.76146 | 3920.970753 | 0.208759687 |
| homeostatic | 9dpa | 88248.32261 | 99682.38838 | 93965.3555 | 0.17576962 |
| homeostatic | 9dpa | 988.4902717 | 1175.792277 | 1082.141274 | 0.250593436 |
| homeostatic | 9dpa | 43.21428784 | 37.41238602 | 40.31333693 | -0.228799883 |
| homeostatic | 9dpa | 6.088477721 | 40.63583193 | 23.36215483 | 2.734695381 |
| homeostatic | 9dpa | 92.65752624 | 47.62851371 | 70.14301997 | -0.957636072 |
| homeostatic | 9dpa | 787.7369177 | 718.732868 | 753.2348928 | -0.128985367 |
| homeostatic | 9dpa | 89.08368247 | 109.5759537 | 99.32981809 | 0.296149337 |
| homeostatic | 9dpa | 29.71871386 | 37.77832918 | 33.74852152 | 0.330327325 |
| homeostatic | 9dpa | 178.4141944 | 141.5165042 | 159.9653493 | -0.334511286 |
| homeostatic | 9dpa | 46.93626482 | 88.67204399 | 67.80415441 | 0.919551289 |
| homeostatic | 9dpa | 5.286060397 | 35.13165166 | 20.20885603 | 2.734612902 |
| homeostatic | 9dpa | 194.53846 | 149.8900875 | 172.2142737 | -0.379909019 |
| homeostatic | 9dpa | 218.0154044 | 173.4848516 | 195.750128 | -0.329730801 |
| homeostatic | 9dpa | 128.1988155 | 179.0283179 | 153.6135667 | 0.480526835 |
| homeostatic | 9dpa | 1156.923848 | 1205.163762 | 1181.043805 | 0.0609904 |
| homeostatic | 9dpa | 241.5123036 | 221.2185536 | 231.3654286 | -0.127381355 |
| homeostatic | 9dpa | 22.07208559 | 30.41128393 | 26.24168476 | 0.467553828 |
| homeostatic | 9dpa | 88.92005242 | 35.71730277 | 62.3186776 | -1.314971539 |
| homeostatic | 9dpa | 6.120701513 | 28.35240863 | 17.23655507 | 2.213276253 |
| homeostatic | 9dpa | 192.7336866 | 161.6562409 | 177.1949638 | -0.251646472 |
| homeostatic | 9dpa | 152.2527238 | 164.9897604 | 158.6212421 | 0.108372407 |
| homeostatic | 9dpa | 39.52390059 | 32.11380191 | 35.81885125 | -0.29876126 |
| homeostatic | 9dpa | 286.6726782 | 304.4015512 | 295.5371147 | 0.089536159 |
| homeostatic | 9dpa | 109.6925669 | 80.26204068 | 94.97730377 | -0.451789324 |
| homeostatic | 9dpa | 68.59241662 | 33.92466965 | 51.25854313 | -1.01423092 |
| homeostatic | 9dpa | 146.9953721 | 136.0201337 | 141.5077529 | -0.108188154 |
| homeostatic | 9dpa | 5482.474796 | 5130.653777 | 5306.564287 | -0.09553439 |
| homeostatic | 9dpa | 108.7101372 | 32.2116106 | 70.46087391 | -1.75243725 |
| homeostatic | 9dpa | 73.5237719 | 16.36272597 | 44.94324894 | -2.163547782 |
| homeostatic | 9dpa | 29.62076207 | 194.8567234 | 112.2387427 | 2.71746809 |
| homeostatic | 9dpa | 4032.814078 | 3767.201245 | 3900.007662 | -0.098745902 |
| homeostatic | 9dpa | 104.7354077 | 30.87184603 | 67.80362687 | -1.763736997 |
| homeostatic | 9dpa | 156.386967 | 221.0118378 | 188.6994024 | 0.497114124 |
| homeostatic | 9dpa | 38.31405814 | 33.03723289 | 35.67564551 | -0.222764242 |
| homeostatic | 9dpa | 54.01710636 | 46.82341206 | 50.42025921 | -0.213795387 |
| homeostatic | 9dpa | 508.2924561 | 531.7787584 | 520.0356073 | 0.060843498 |
| homeostatic | 9dpa | 149.2552363 | 138.0854809 | 143.6703586 | -0.11135628 |
| homeostatic | 9dpa | 858.0793391 | 945.6224345 | 901.8508868 | 0.139292673 |
| homeostatic | 9dpa | 27.21286368 | 35.57346249 | 31.39316309 | 0.392042727 |
| homeostatic | 9dpa | 2082.667528 | 1773.274761 | 1927.971144 | -0.232238441 |
| homeostatic | 9dpa | 29.48241571 | 74.71192368 | 52.0971697 | 1.342764229 |

| | | | | | |
|---|---|---|---|---|---|
| homeostatic | 9dpa | 55.3953972 | 31.27363255 | 43.33451487 | -0.825236108 |
| homeostatic | 9dpa | 116.7730805 | 105.3251919 | 111.0491362 | -0.153372171 |
| homeostatic | 9dpa | 675.1117953 | 640.273936 | 657.6928656 | -0.074277728 |
| homeostatic | 9dpa | 274.4901583 | 300.2046614 | 287.3474098 | 0.129083706 |
| homeostatic | 9dpa | 73.55028435 | 56.52402023 | 65.03715229 | -0.390715925 |
| homeostatic | 9dpa | 24.50554642 | 31.19454781 | 27.85004711 | 0.335849346 |
| homeostatic | 9dpa | 37.40631443 | 24.30422289 | 30.85526866 | -0.628508671 |
| homeostatic | 9dpa | 45.30790149 | 34.30309438 | 39.80549793 | -0.397213849 |
| homeostatic | 9dpa | 116.8281869 | 71.885116 | 94.35665143 | -0.700421784 |
| homeostatic | 9dpa | 28.84315585 | 34.58558905 | 31.71437245 | 0.26123975 |
| homeostatic | 9dpa | 36.07342097 | 27.93892347 | 32.00617222 | -0.359553638 |
| homeostatic | 9dpa | 82.08201533 | 105.9148217 | 93.99841853 | 0.367100301 |
| homeostatic | 9dpa | 38.4091824 | 15.37535284 | 26.89226762 | -1.321081987 |
| homeostatic | 9dpa | 76.80045031 | 39.42843188 | 58.1144411 | -0.963725636 |
| homeostatic | 9dpa | 61.66859267 | 46.65374847 | 54.16117057 | -0.402694152 |
| homeostatic | 9dpa | 110.7626416 | 158.1005206 | 134.4315811 | 0.513635161 |
| homeostatic | 9dpa | 52.02774915 | 46.47123303 | 49.24949109 | -0.163058976 |
| homeostatic | 9dpa | 415.8211168 | 455.581067 | 435.7010919 | 0.127495766 |
| homeostatic | 9dpa | 5.862978547 | 38.75838381 | 22.31068118 | 2.721594476 |
| homeostatic | 9dpa | 201.202864 | 217.8746062 | 209.5387351 | 0.118327644 |
| homeostatic | 9dpa | 771.0767974 | 711.3095549 | 741.1931762 | -0.116489991 |
| homeostatic | 9dpa | 44.48032753 | 23.63624108 | 34.05828431 | -0.91389973 |
| homeostatic | 9dpa | 15745.52155 | 16836.13561 | 16290.82858 | 0.096714418 |
| homeostatic | 9dpa | 55.45681668 | 47.8630498 | 51.65993324 | -0.212946272 |
| homeostatic | 9dpa | 557.5928108 | 353.6620939 | 455.6274523 | -0.65587195 |
| homeostatic | 9dpa | 172.1199183 | 153.6092012 | 162.8645598 | -0.167092908 |
| homeostatic | 9dpa | 51.74603654 | 44.63558546 | 48.190811 | -0.210693281 |
| homeostatic | 9dpa | 844.2931502 | 1109.518882 | 976.9060161 | 0.393722102 |
| homeostatic | 9dpa | 121.4119598 | 155.8897453 | 138.6508526 | 0.360900967 |
| homeostatic | 9dpa | 230.633839 | 300.9085389 | 265.7711889 | 0.385554901 |
| homeostatic | 9dpa | 298.5998612 | 273.5711971 | 286.0855291 | -0.131468006 |
| homeostatic | 9dpa | 139.5544541 | 151.0961665 | 145.3253103 | 0.12296442 |
| homeostatic | 9dpa | 103.688377 | 114.351407 | 109.019892 | 0.140168436 |
| homeostatic | 9dpa | 92.80499498 | 14.17448693 | 53.48974096 | -2.71070421 |
| homeostatic | 9dpa | 12.37503388 | 39.91766501 | 26.14634945 | 1.691316449 |
| homeostatic | 9dpa | 48310.77079 | 45093.86466 | 46702.31773 | -0.09940284 |
| homeostatic | 9dpa | 53.35281391 | 18.24333752 | 35.79807571 | -1.550113301 |
| homeostatic | 9dpa | 101.5162483 | 68.81571744 | 85.16598286 | -0.558550979 |
| homeostatic | 9dpa | 9.921963694 | 65.17039108 | 37.54617739 | 2.713143408 |
| homeostatic | 9dpa | 69.71206974 | 99.23437856 | 84.47322415 | 0.506846318 |
| homeostatic | 9dpa | 84.96380222 | 67.6774231 | 76.32061266 | -0.330099654 |
| homeostatic | 9dpa | 1219.266107 | 1115.56529 | 1167.415698 | -0.127782266 |
| homeostatic | 9dpa | 219.5303812 | 245.5767924 | 232.5535868 | 0.164458739 |
| homeostatic | 9dpa | 633.0916093 | 611.4825576 | 622.2870834 | -0.05024672 |
| homeostatic | 9dpa | 135.0628951 | 145.0918862 | 140.0773907 | 0.108288843 |

| | | | | | |
|---|---|---|---|---|---|
| homeostatic | 9dpa | 40.14854 | 32.27525741 | 36.21189871 | -0.328062859 |
| homeostatic | 9dpa | 75.82635954 | 11.61273191 | 43.71954572 | -2.71017322 |
| homeostatic | 9dpa | 88.33977219 | 75.27201371 | 81.80589295 | -0.230533649 |
| homeostatic | 9dpa | 58.17002943 | 8.849229351 | 33.50962939 | -2.712085624 |
| homeostatic | 9dpa | 550.7188197 | 477.8390157 | 514.2789177 | -0.206645432 |
| homeostatic | 9dpa | 93.33241359 | 107.7718219 | 100.5521177 | 0.21460221 |
| homeostatic | 9dpa | 8.346411154 | 36.75643045 | 22.5514208 | 2.141081784 |
| homeostatic | 9dpa | 8.054768632 | 35.90775712 | 21.98126288 | 2.156582591 |
| homeostatic | 9dpa | 8.834262371 | 57.89254237 | 33.36340237 | 2.712104868 |
| homeostatic | 9dpa | 177.7156885 | 220.5094764 | 199.1125825 | 0.309440999 |
| homeostatic | 9dpa | 55.31915135 | 17.10038097 | 36.20976616 | -1.693208949 |
| homeostatic | 9dpa | 47.01346275 | 35.32287243 | 41.16816759 | -0.426462408 |
| homeostatic | 9dpa | 77.28623723 | 42.0175454 | 59.65189131 | -0.880161098 |
| homeostatic | 9dpa | 451.7384696 | 403.2673044 | 427.502887 | -0.162472985 |
| homeostatic | 9dpa | 24899.32056 | 28852.58994 | 26875.95525 | 0.212583106 |
| homeostatic | 9dpa | 350.8880754 | 149.5054289 | 250.1967522 | -1.23088808 |
| homeostatic | 9dpa | 212.3570434 | 177.8486756 | 195.1028595 | -0.259667894 |
| homeostatic | 9dpa | 69.31956973 | 133.2338158 | 101.2766928 | 0.941608113 |
| homeostatic | 9dpa | 96.75017854 | 113.3325464 | 105.0413625 | 0.230530038 |
| homeostatic | 9dpa | 146.5282012 | 69.68913916 | 108.1086702 | -1.073925757 |
| homeostatic | 9dpa | 49.32697122 | 76.3525065 | 62.83973886 | 0.630264769 |
| homeostatic | 9dpa | 171.9195326 | 183.3193155 | 177.6194241 | 0.090253369 |
| homeostatic | 9dpa | 43.75895482 | 55.73119029 | 49.74507256 | 0.355133574 |
| homeostatic | 9dpa | 31.1107386 | 17.42765432 | 24.26919646 | -0.841192384 |
| homeostatic | 9dpa | 53.81237544 | 8.251151618 | 31.03176353 | -2.709987377 |
| homeostatic | 9dpa | 307.1185711 | 340.9263466 | 324.0224589 | 0.150754649 |
| homeostatic | 9dpa | 124.7222617 | 88.48044712 | 106.6013544 | -0.490483229 |
| homeostatic | 9dpa | 160.4255572 | 120.4416321 | 140.4335946 | -0.40965705 |
| homeostatic | 9dpa | 39.08602268 | 27.68991049 | 33.38796659 | -0.514724938 |
| homeostatic | 9dpa | 438.4266308 | 370.2630484 | 404.3448396 | -0.245506356 |
| homeostatic | 9dpa | 451.5834899 | 475.4646308 | 463.5240604 | 0.072047578 |
| homeostatic | 9dpa | 22.2254388 | 3.339331831 | 12.78238531 | -2.721825469 |
| homeostatic | 9dpa | 678.2228398 | 630.692121 | 654.4574804 | -0.103972976 |
| homeostatic | 9dpa | 594.9207433 | 637.9170093 | 616.4188763 | 0.098302388 |
| homeostatic | 9dpa | 402.2586928 | 442.097443 | 422.1780679 | 0.138328945 |
| homeostatic | 9dpa | 42.66288655 | 32.66686644 | 37.66487649 | -0.395008781 |
| homeostatic | 9dpa | 117.2304641 | 92.01883732 | 104.6246507 | -0.351306114 |
| homeostatic | 9dpa | 541.8049171 | 469.7512601 | 505.7780886 | -0.206398208 |
| homeostatic | 9dpa | 153.8472002 | 178.4287714 | 166.1379858 | 0.210137623 |
| homeostatic | 9dpa | 172.9554228 | 286.0631405 | 229.5092816 | 0.726453725 |
| homeostatic | 9dpa | 142.3389811 | 112.2726697 | 127.3058254 | -0.346522203 |
| homeostatic | 9dpa | 151.4297949 | 43.88586806 | 97.65783145 | -1.787191037 |
| homeostatic | 9dpa | 29.49065274 | 191.4345538 | 110.4626033 | 2.698800102 |
| homeostatic | 9dpa | 103.3397142 | 81.67058446 | 92.50514932 | -0.340552091 |
| homeostatic | 9dpa | 38.57006439 | 27.23251898 | 32.90129168 | -0.51342051 |

| | | | | | |
|---|---|---|---|---|---|
| homeostatic | 9dpa | 8.568968645 | 55.9656342 | 32.26730142 | 2.704995514 |
| homeostatic | 9dpa | 4180.684687 | 3984.198102 | 4082.441394 | -0.068935657 |
| homeostatic | 9dpa | 47.51485724 | 60.69493636 | 54.1048968 | 0.358833264 |
| homeostatic | 9dpa | 180.3208176 | 165.9403231 | 173.1305703 | -0.119801585 |
| homeostatic | 9dpa | 47.51196042 | 36.83346182 | 42.17271112 | -0.376770247 |
| homeostatic | 9dpa | 54.58172528 | 8.348329577 | 31.46502743 | -2.704079974 |
| homeostatic | 9dpa | 54.58172528 | 8.348329577 | 31.46502743 | -2.704079974 |
| homeostatic | 9dpa | 86.11461431 | 74.87799387 | 80.49630409 | -0.191645122 |
| homeostatic | 9dpa | 43.46447218 | 64.45467824 | 53.95957521 | 0.571113292 |
| homeostatic | 9dpa | 19.9915112 | 46.64627232 | 33.31889176 | 1.221007423 |
| homeostatic | 9dpa | 113.8900947 | 144.5964532 | 129.2432739 | 0.342637716 |
| homeostatic | 9dpa | 569.035877 | 593.0457253 | 581.0408011 | 0.065048863 |
| homeostatic | 9dpa | 1373.301666 | 1513.142316 | 1443.221991 | 0.139862869 |
| homeostatic | 9dpa | 855.2215927 | 796.3402213 | 825.780907 | -0.104606487 |
| homeostatic | 9dpa | 268.6649895 | 293.3464657 | 281.0057276 | 0.126618382 |
| homeostatic | 9dpa | 8740.323381 | 9400.048165 | 9070.185773 | 0.105120483 |
| homeostatic | 9dpa | 180.6590646 | 157.6197436 | 169.1394041 | -0.195031965 |
| homeostatic | 9dpa | 66.66206229 | 88.43592057 | 77.54899143 | 0.406599646 |
| homeostatic | 9dpa | 71.89897971 | 28.84206218 | 50.37052095 | -1.320010158 |
| homeostatic | 9dpa | 54.62785999 | 61.77688496 | 58.20237248 | 0.168396894 |
| homeostatic | 9dpa | 30.9102717 | 24.90170354 | 27.90598762 | -0.312705547 |
| homeostatic | 9dpa | 78610.04508 | 89246.58396 | 83928.31452 | 0.183092432 |
| homeostatic | 9dpa | 179.2807685 | 128.9487158 | 154.1147421 | -0.475527183 |
| homeostatic | 9dpa | 326.2745392 | 295.7129296 | 310.9937344 | -0.138967593 |
| homeostatic | 9dpa | 62.59207546 | 88.56135327 | 75.57671437 | 0.499001536 |
| homeostatic | 9dpa | 59.67357881 | 24.71925865 | 42.19641873 | -1.271219742 |
| homeostatic | 9dpa | 26.90224757 | 88.07274814 | 57.48749785 | 1.711460447 |
| homeostatic | 9dpa | 203.5851657 | 191.7025799 | 197.6438728 | -0.091552374 |
| homeostatic | 9dpa | 42.3532984 | 61.09270727 | 51.72300283 | 0.528923733 |
| homeostatic | 9dpa | 45.89005911 | 10.39462375 | 28.14234143 | -2.141923509 |
| homeostatic | 9dpa | 80.29837762 | 18.27424923 | 49.28631342 | -2.136263813 |
| homeostatic | 9dpa | 106.4850068 | 207.5014616 | 156.9932342 | 0.963333917 |
| homeostatic | 9dpa | 41.96235992 | 16.6486723 | 29.30551611 | -1.335198164 |
| homeostatic | 9dpa | 23.89415485 | 56.64705628 | 40.27060556 | 1.245312865 |
| homeostatic | 9dpa | 65.0014674 | 92.91061988 | 78.95604364 | 0.518151608 |
| homeostatic | 9dpa | 148.6907712 | 158.9889959 | 153.8398836 | 0.093573355 |
| homeostatic | 9dpa | 45.61702011 | 35.69828162 | 40.65765087 | -0.358482328 |
| homeostatic | 9dpa | 35.76118269 | 43.87167617 | 39.81642943 | 0.290388129 |
| homeostatic | 9dpa | 49.36637732 | 40.2016035 | 44.78399041 | -0.308021386 |
| homeostatic | 9dpa | 36.47172381 | 8.181362985 | 22.3265434 | -2.148001613 |
| homeostatic | 9dpa | 73.76170157 | 36.74055129 | 55.25112643 | -1.002771096 |
| homeostatic | 9dpa | 197.417373 | 182.145026 | 189.7811995 | -0.117082937 |
| homeostatic | 9dpa | 35.10368348 | 14.92770419 | 25.01569384 | -1.232650832 |
| homeostatic | 9dpa | 102.5343783 | 55.06169471 | 78.7980365 | -0.897894401 |
| homeostatic | 9dpa | 36.96529432 | 42.89185489 | 39.9285746 | 0.228758003 |

| | | | | | |
|---|---|---|---|---|---|
| homeostatic | 9dpa | 1002.476966 | 904.483925 | 953.4804456 | -0.147969788 |
| homeostatic | 9dpa | 50873.03625 | 58257.33003 | 54565.18314 | 0.195558653 |
| homeostatic | 9dpa | 41.54178663 | 9.245368053 | 25.39357734 | -2.165452344 |
| homeostatic | 9dpa | 130.0929736 | 52.52353574 | 91.30825469 | -1.308300346 |
| homeostatic | 9dpa | 70.65835855 | 62.31123176 | 66.48479516 | -0.180001689 |
| homeostatic | 9dpa | 321.217269 | 302.4724942 | 311.8448816 | -0.086818997 |
| homeostatic | 9dpa | 155.4839577 | 141.1198564 | 148.3019071 | -0.145733253 |
| homeostatic | 9dpa | 21.19986412 | 53.13698159 | 37.16842286 | 1.322384859 |
| homeostatic | 9dpa | 76.98763634 | 31.91126871 | 54.44945253 | -1.266535272 |
| homeostatic | 9dpa | 183.4764646 | 195.6520016 | 189.5642331 | 0.096962351 |
| homeostatic | 9dpa | 96.37272098 | 84.05973566 | 90.21622832 | -0.209218666 |
| homeostatic | 9dpa | 81.86626254 | 57.25139623 | 69.55882938 | -0.514862052 |
| homeostatic | 9dpa | 17.12623792 | 40.20630305 | 28.66627049 | 1.22964097 |
| homeostatic | 9dpa | 486.6383747 | 378.7923731 | 432.7153739 | -0.362621522 |
| homeostatic | 9dpa | 185.3222891 | 173.4156749 | 179.368982 | -0.093710565 |
| homeostatic | 9dpa | 850.0426254 | 979.1773303 | 914.6099779 | 0.203355361 |
| homeostatic | 9dpa | 40.35509426 | 22.68022681 | 31.51766054 | -0.826640711 |
| homeostatic | 9dpa | 362.0189323 | 157.4398483 | 259.7293903 | -1.201741975 |
| homeostatic | 9dpa | 66.63064058 | 57.31269729 | 61.97166893 | -0.212718285 |
| homeostatic | 9dpa | 52.00715145 | 21.53903152 | 36.77309148 | -1.269754865 |
| homeostatic | 9dpa | 51.81636406 | 26.9443217 | 39.38034288 | -0.938401186 |
| homeostatic | 9dpa | 649.3486488 | 762.130571 | 705.7396099 | 0.231954587 |
| homeostatic | 9dpa | 315.9347492 | 251.2185088 | 283.576629 | -0.333912608 |
| homeostatic | 9dpa | 28.53142687 | 21.45742023 | 24.99442355 | -0.41774917 |
| homeostatic | 9dpa | 389.2193039 | 437.0262136 | 413.1227588 | 0.165208784 |
| homeostatic | 9dpa | 4.729632987 | 30.73313251 | 17.73138275 | 2.701557228 |
| homeostatic | 9dpa | 37.95827247 | 20.94596551 | 29.45211899 | -0.852415797 |
| homeostatic | 9dpa | 33.06089804 | 40.59117728 | 36.82603766 | 0.277490464 |
| homeostatic | 9dpa | 59.01909813 | 51.54033002 | 55.27971407 | -0.181310115 |
| homeostatic | 9dpa | 65.97060519 | 10.18496208 | 38.07778364 | -2.691391853 |
| homeostatic | 9dpa | 25.40578436 | 32.41351135 | 28.90964785 | 0.346265117 |
| homeostatic | 9dpa | 99.20167505 | 65.37071355 | 82.2861943 | -0.59923556 |
| homeostatic | 9dpa | 90.86186023 | 61.94067261 | 76.40126642 | -0.547828192 |
| homeostatic | 9dpa | 97.08001163 | 65.1227959 | 81.10140377 | -0.581475487 |
| homeostatic | 9dpa | 61.52770489 | 44.31838824 | 52.92304657 | -0.476619279 |
| homeostatic | 9dpa | 40.06398689 | 30.28067012 | 35.17232851 | -0.414712158 |
| homeostatic | 9dpa | 55.85786273 | 40.7569244 | 48.30739357 | -0.453889036 |
| homeostatic | 9dpa | 552.8408697 | 607.8966908 | 580.3687803 | 0.135743029 |
| homeostatic | 9dpa | 78.47360259 | 196.1701523 | 137.3218774 | 1.322199775 |
| homeostatic | 9dpa | 61.94032704 | 72.33915541 | 67.13974123 | 0.212013562 |
| homeostatic | 9dpa | 30.75611442 | 36.71061517 | 33.7333648 | 0.237516702 |
| homeostatic | 9dpa | 22.37113515 | 73.61641289 | 47.99377402 | 1.718952857 |
| homeostatic | 9dpa | 217.7443372 | 200.8307523 | 209.2875447 | -0.112972754 |
| homeostatic | 9dpa | 104.5299873 | 93.57505625 | 99.05252178 | -0.165583275 |
| homeostatic | 9dpa | 726.094403 | 778.7928594 | 752.4436312 | 0.103462771 |

| | | | | | |
|---|---|---|---|---|---|
| homeostatic | 9dpa | 84.01564715 | 69.20173702 | 76.60869208 | -0.281161046 |
| homeostatic | 9dpa | 144.345985 | 161.9547689 | 153.1503769 | 0.167701119 |
| homeostatic | 9dpa | 2174.556429 | 2314.135738 | 2244.346084 | 0.09065056 |
| homeostatic | 9dpa | 17.41101455 | 33.03292797 | 25.22197126 | 0.925802315 |
| homeostatic | 9dpa | 44.23745792 | 34.97058266 | 39.60402029 | -0.345910638 |
| homeostatic | 9dpa | 26.38159978 | 11.22353652 | 18.80256815 | -1.225628738 |
| homeostatic | 9dpa | 83.22687931 | 12.94425987 | 48.08556959 | -2.685240786 |
| homeostatic | 9dpa | 189.8764737 | 216.2733061 | 203.0748899 | 0.183010618 |
| homeostatic | 9dpa | 37.35672738 | 31.20229755 | 34.27951247 | -0.247598861 |
| homeostatic | 9dpa | 54555.327 | 60016.9138 | 57286.1204 | 0.137664018 |
| homeostatic | 9dpa | 81.05181175 | 60.96827195 | 71.01004185 | -0.412209233 |
| homeostatic | 9dpa | 69.21453588 | 62.31017933 | 65.7623576 | -0.160489465 |
| homeostatic | 9dpa | 111.5145943 | 86.49321697 | 99.00390565 | -0.365794916 |
| homeostatic | 9dpa | 6.088477721 | 39.38474468 | 22.7366112 | 2.690588722 |
| homeostatic | 9dpa | 26.65038612 | 34.74949837 | 30.69994225 | 0.39320731 |
| homeostatic | 9dpa | 1308.666164 | 1447.939375 | 1378.302769 | 0.1470158 |
| homeostatic | 9dpa | 302.4988249 | 328.8959121 | 315.6973685 | 0.124679206 |
| homeostatic | 9dpa | 25.38135176 | 19.6043815 | 22.49286663 | -0.376924245 |
| homeostatic | 9dpa | 16.8687432 | 39.21092274 | 28.03983297 | 1.214435045 |
| homeostatic | 9dpa | 45.50524913 | 63.6973004 | 54.60127477 | 0.487568087 |
| homeostatic | 9dpa | 11.95223732 | 51.37102633 | 31.66163183 | 2.103547085 |
| homeostatic | 9dpa | 447.4880598 | 348.907969 | 398.1980144 | -0.357530183 |
| homeostatic | 9dpa | 39.52995315 | 58.37393775 | 48.95194545 | 0.555795296 |
| homeostatic | 9dpa | 40.43526207 | 32.35650332 | 36.3958827 | -0.327144445 |
| homeostatic | 9dpa | 17.75548339 | 2.750383873 | 10.25293363 | -2.703537964 |
| homeostatic | 9dpa | 42.25131944 | 52.36101211 | 47.30616578 | 0.309457671 |
| homeostatic | 9dpa | 30.00187444 | 37.58126013 | 33.79156728 | 0.339529747 |
| homeostatic | 9dpa | 29.82248925 | 18.17095703 | 23.99672314 | -0.722584746 |
| homeostatic | 9dpa | 604.7331649 | 575.125503 | 589.929334 | -0.068986201 |
| homeostatic | 9dpa | 1483.27306 | 1309.961782 | 1396.617421 | -0.17954003 |
| homeostatic | 9dpa | 340.4040857 | 252.0847526 | 296.2444192 | -0.431427854 |
| homeostatic | 9dpa | 87.60704126 | 119.7146241 | 103.6608327 | 0.451553889 |
| homeostatic | 9dpa | 135.9862026 | 109.5480311 | 122.7671169 | -0.310349383 |
| homeostatic | 9dpa | 13.98094884 | 43.87941914 | 28.93018399 | 1.645756416 |
| homeostatic | 9dpa | 35.03599657 | 26.91872262 | 30.9773596 | -0.386968007 |
| homeostatic | 9dpa | 163.7759903 | 186.6267275 | 175.2013589 | 0.191180133 |
| homeostatic | 9dpa | 159.2382699 | 141.4211752 | 150.3297225 | -0.167926412 |
| homeostatic | 9dpa | 60.76782858 | 37.70004221 | 49.23393539 | -0.678407642 |
| homeostatic | 9dpa | 118.0598873 | 35.30110521 | 76.68049627 | -1.741383883 |
| homeostatic | 9dpa | 28.56954191 | 19.00532347 | 23.78743269 | -0.595480146 |
| homeostatic | 9dpa | 51.63634523 | 8.014396394 | 29.82537081 | -2.68256476 |
| homeostatic | 9dpa | 123.7273681 | 111.6203943 | 117.6738812 | -0.154097186 |
| homeostatic | 9dpa | 8.34346947 | 53.65776386 | 31.00061667 | 2.682626689 |
| homeostatic | 9dpa | 99.46566526 | 30.50426042 | 64.98496284 | -1.705166918 |
| homeostatic | 9dpa | 126.6822129 | 117.2404015 | 121.9613072 | -0.111038874 |

| | | | | | |
|---|---|---|---|---|---|
| homeostatic | 9dpa | 85.74671564 | 19.20115803 | 52.47393683 | -2.155352884 |
| homeostatic | 9dpa | 23.46878515 | 57.14429411 | 40.30653963 | 1.282412273 |
| homeostatic | 9dpa | 136.9152361 | 112.1094381 | 124.5123371 | -0.280747135 |
| homeostatic | 9dpa | 47.24747118 | 19.67567971 | 33.46157545 | -1.256888258 |
| homeostatic | 9dpa | 74.16018251 | 11.61273191 | 42.88645721 | -2.678190793 |
| homeostatic | 9dpa | 96.3738385 | 52.40763835 | 74.39073843 | -0.875934667 |
| homeostatic | 9dpa | 35.17784296 | 48.73369618 | 41.95576957 | 0.475374689 |
| homeostatic | 9dpa | 115.1641327 | 133.5459809 | 124.3550568 | 0.207422513 |
| homeostatic | 9dpa | 234.5013539 | 280.891581 | 257.6964674 | 0.258366862 |
| homeostatic | 9dpa | 25.65451309 | 32.60116231 | 29.1278377 | 0.358290921 |
| homeostatic | 9dpa | 79.12573692 | 60.41505608 | 69.7703965 | -0.396866172 |
| homeostatic | 9dpa | 187.1398392 | 244.8802941 | 216.0100666 | 0.386298808 |
| homeostatic | 9dpa | 185.8979836 | 160.8337588 | 173.3658712 | -0.21488832 |
| homeostatic | 9dpa | 142.88939 | 182.0026813 | 162.4460357 | 0.350523222 |
| homeostatic | 9dpa | 561.4778845 | 695.0734818 | 628.2756831 | 0.306618341 |
| homeostatic | 9dpa | 45.29937951 | 14.31931226 | 29.80934589 | -1.656312204 |
| homeostatic | 9dpa | 45.86128695 | 38.22476018 | 42.04302357 | -0.274277002 |
| homeostatic | 9dpa | 480.5933305 | 434.5472237 | 457.5702771 | -0.144040558 |
| homeostatic | 9dpa | 25.61019554 | 5.583798376 | 15.59699696 | -2.198903557 |
| homeostatic | 9dpa | 14.34146467 | 27.04146502 | 20.69146484 | 0.921145771 |
| homeostatic | 9dpa | 50.08511414 | 95.30554523 | 72.69532969 | 0.926318212 |
| homeostatic | 9dpa | 31.83777189 | 20.53080778 | 26.18428984 | -0.624262388 |
| homeostatic | 9dpa | 18.91853195 | 81.34261759 | 50.13057477 | 2.105363136 |
| homeostatic | 9dpa | 38.72610128 | 6.010797295 | 22.36844929 | -2.681038098 |
| homeostatic | 9dpa | 25.43259924 | 48.58967357 | 37.0111364 | 0.935742563 |
| homeostatic | 9dpa | 21.50449985 | 33.72626828 | 27.61538406 | 0.636113944 |
| homeostatic | 9dpa | 402.8736236 | 373.6088385 | 388.241231 | -0.106805073 |
| homeostatic | 9dpa | 106.3869631 | 96.35318296 | 101.370073 | -0.141065905 |
| homeostatic | 9dpa | 28.44612913 | 55.75599783 | 42.10106348 | 0.971213536 |
| homeostatic | 9dpa | 27.80736698 | 34.14263571 | 30.97500135 | 0.280197813 |
| homeostatic | 9dpa | 97.29461599 | 72.03745271 | 84.66603435 | -0.42729688 |
| homeostatic | 9dpa | 108.8364676 | 82.21165194 | 95.52405977 | -0.40129497 |
| homeostatic | 9dpa | 49.49341547 | 95.2934678 | 72.39344164 | 0.945798016 |
| homeostatic | 9dpa | 4.729632987 | 30.31694723 | 17.52329011 | 2.683289643 |
| homeostatic | 9dpa | 195.3443808 | 237.7936795 | 216.5690301 | 0.284987316 |
| homeostatic | 9dpa | 38.85985424 | 48.05038152 | 43.45511788 | 0.306440432 |
| homeostatic | 9dpa | 125.9656021 | 244.210626 | 185.0881141 | 0.954529942 |
| homeostatic | 9dpa | 32.56360432 | 27.22723565 | 29.89541998 | -0.274825399 |
| homeostatic | 9dpa | 12213.03237 | 11460.07497 | 11836.55367 | -0.091765184 |
| homeostatic | 9dpa | 1323.038348 | 1640.937454 | 1481.987901 | 0.311149168 |
| homeostatic | 9dpa | 14.43642568 | 27.76612866 | 21.10127717 | 0.943695475 |
| homeostatic | 9dpa | 28.20020886 | 20.27588538 | 24.23804712 | -0.480499061 |
| homeostatic | 9dpa | 178.3772946 | 194.6493455 | 186.5133201 | 0.132031564 |
| homeostatic | 9dpa | 25.75216297 | 62.26175125 | 44.00695711 | 1.271515844 |
| homeostatic | 9dpa | 150.8589403 | 141.7474279 | 146.3031841 | -0.091090007 |

| | | | | | |
|---|---|---|---|---|---|
| homeostatic | 9dpa | 239.846528 | 258.0178826 | 248.9322053 | 0.103806304 |
| homeostatic | 9dpa | 145.271866 | 113.7754118 | 129.5236389 | -0.352688427 |
| homeostatic | 9dpa | 125.3255753 | 161.5499686 | 143.437772 | 0.366099342 |
| homeostatic | 9dpa | 1202.059392 | 1361.951872 | 1282.005632 | 0.179337897 |
| homeostatic | 9dpa | 6360.23879 | 6648.079297 | 6504.159044 | 0.063998914 |
| homeostatic | 9dpa | 43.61604713 | 52.37846383 | 47.99725548 | 0.259017329 |
| homeostatic | 9dpa | 19.33581279 | 61.61056413 | 40.47318846 | 1.670136536 |
| homeostatic | 9dpa | 84.63505363 | 101.7946546 | 93.21485413 | 0.269227524 |
| homeostatic | 9dpa | 11.04945957 | 70.33522439 | 40.69234198 | 2.668733376 |
| homeostatic | 9dpa | 821.2487351 | 775.4392984 | 798.3440168 | -0.080634981 |
| homeostatic | 9dpa | 1047.101498 | 1162.274772 | 1104.688135 | 0.15124863 |
| homeostatic | 9dpa | 1693.883467 | 1863.098087 | 1778.490777 | 0.137555507 |
| homeostatic | 9dpa | 1896.591802 | 1698.752813 | 1797.672308 | -0.159768501 |
| homeostatic | 9dpa | 370.5597419 | 341.1222975 | 355.8410197 | -0.119392531 |
| homeostatic | 9dpa | 1040.264995 | 983.4372635 | 1011.851129 | -0.08162277 |
| homeostatic | 9dpa | 7.89247112 | 50.34776017 | 29.12011565 | 2.670359066 |
| homeostatic | 9dpa | 55.35575842 | 27.91242853 | 41.63409347 | -0.983909693 |
| homeostatic | 9dpa | 64.77004878 | 41.17617711 | 52.97311295 | -0.653665262 |
| homeostatic | 9dpa | 37.25986774 | 57.53214577 | 47.39600675 | 0.62925868 |
| homeostatic | 9dpa | 147.5202038 | 130.160609 | 138.8404064 | -0.176416184 |
| homeostatic | 9dpa | 50.41391083 | 70.9430493 | 60.67848007 | 0.49304476 |
| homeostatic | 9dpa | 128.490016 | 99.19349006 | 113.841753 | -0.376886386 |
| homeostatic | 9dpa | 3220.106333 | 2871.853024 | 3045.979679 | -0.164526498 |
| homeostatic | 9dpa | 5557.424274 | 4866.830087 | 5212.127181 | -0.191490413 |
| homeostatic | 9dpa | 34.24700499 | 5.342930929 | 19.79496796 | -2.67292372 |
| homeostatic | 9dpa | 50.97074818 | 97.95586204 | 74.46330511 | 0.944381243 |
| homeostatic | 9dpa | 72.73389571 | 92.10180204 | 82.41784888 | 0.346170978 |
| homeostatic | 9dpa | 96.76158592 | 30.16827202 | 63.46492897 | -1.680980878 |
| homeostatic | 9dpa | 393.6246134 | 355.4023772 | 374.5134953 | -0.150090203 |
| homeostatic | 9dpa | 1587.871783 | 1460.056206 | 1523.963994 | -0.120664555 |
| homeostatic | 9dpa | 2625.95783 | 3274.883503 | 2950.420667 | 0.318582755 |
| homeostatic | 9dpa | 1164.196542 | 1222.637646 | 1193.417094 | 0.072952667 |
| homeostatic | 9dpa | 40.59189689 | 73.84981711 | 57.220857 | 0.864423846 |
| homeostatic | 9dpa | 52.70294294 | 66.44381517 | 59.57337905 | 0.322968738 |
| homeostatic | 9dpa | 325.8578247 | 260.503476 | 293.1806503 | -0.322057637 |
| homeostatic | 9dpa | 71.97850116 | 44.48706317 | 58.23278217 | -0.689105628 |
| homeostatic | 9dpa | 139.2645557 | 71.83860408 | 105.5515799 | -0.955908635 |
| homeostatic | 9dpa | 166.8099775 | 134.5530048 | 150.6814911 | -0.312531525 |
| homeostatic | 9dpa | 39.16686024 | 30.27216926 | 34.71951475 | -0.377535016 |
| homeostatic | 9dpa | 62.91427233 | 47.48607218 | 55.20017225 | -0.403488122 |
| homeostatic | 9dpa | 70.96479266 | 55.2902725 | 63.12753258 | -0.355326463 |
| homeostatic | 9dpa | 171.4508874 | 478.279706 | 324.8652967 | 1.480154746 |
| homeostatic | 9dpa | 25.98780604 | 85.82565499 | 55.90673051 | 1.722958786 |
| homeostatic | 9dpa | 27.86632164 | 15.12762427 | 21.49697296 | -0.87771018 |
| homeostatic | 9dpa | 85.44523227 | 44.86293479 | 65.15408353 | -0.929270288 |

| | | | | | |
|---|---|---|---|---|---|
| homeostatic | 9dpa | 56.56380038 | 83.87261288 | 70.21820663 | 0.561872168 |
| homeostatic | 9dpa | 426.4166784 | 356.2205106 | 391.3185945 | -0.261108571 |
| homeostatic | 9dpa | 109.7292882 | 193.5892639 | 151.6592761 | 0.819893874 |
| homeostatic | 9dpa | 106.5081179 | 117.8645196 | 112.1863187 | 0.136924316 |
| homeostatic | 9dpa | 89.21736302 | 68.02616395 | 78.62176348 | -0.399628877 |
| homeostatic | 9dpa | 195.6498135 | 361.2839533 | 278.4668834 | 0.884504477 |
| homeostatic | 9dpa | 186.380631 | 152.7279562 | 169.5542936 | -0.290545388 |
| homeostatic | 9dpa | 32.16358035 | 23.31715588 | 27.74036811 | -0.477358354 |
| homeostatic | 9dpa | 30.59639635 | 35.30490441 | 32.95065038 | 0.215761483 |
| homeostatic | 9dpa | 259.381319 | 336.1697595 | 297.7755393 | 0.375502033 |
| homeostatic | 9dpa | 54.61140631 | 40.28220025 | 47.44680328 | -0.436133413 |
| homeostatic | 9dpa | 22.83378737 | 30.22183295 | 26.52781016 | 0.397315376 |
| homeostatic | 9dpa | 433.4233591 | 476.9062706 | 455.1648148 | 0.137952742 |
| homeostatic | 9dpa | 872.6937949 | 968.2884442 | 920.4911196 | 0.151010491 |
| homeostatic | 9dpa | 113.7879226 | 84.51040378 | 99.14916317 | -0.424284611 |
| homeostatic | 9dpa | 112.8061494 | 17.86542529 | 65.33578733 | -2.656143259 |
| homeostatic | 9dpa | 49.47689284 | 93.98245335 | 71.72967309 | 0.925638175 |
| homeostatic | 9dpa | 550.2717693 | 666.9478063 | 608.6097878 | 0.27786037 |
| homeostatic | 9dpa | 118.9983067 | 164.8037339 | 141.9010203 | 0.467157033 |
| homeostatic | 9dpa | 37.76889698 | 32.33247579 | 35.05068638 | -0.228631735 |
| homeostatic | 9dpa | 274.9759829 | 236.5075299 | 255.7417564 | -0.21824329 |
| homeostatic | 9dpa | 172.4946038 | 204.4931548 | 188.4938793 | 0.242063894 |
| homeostatic | 9dpa | 65.30578039 | 80.36186368 | 72.83382203 | 0.294665962 |
| homeostatic | 9dpa | 98.66590371 | 67.66018778 | 83.16304575 | -0.540912291 |
| homeostatic | 9dpa | 500.9411061 | 607.6917316 | 554.3164188 | 0.279079561 |
| homeostatic | 9dpa | 7.233556333 | 45.711551 | 26.47255366 | 2.661140448 |
| homeostatic | 9dpa | 38.63424804 | 49.14553976 | 43.8898939 | 0.3454303 |
| homeostatic | 9dpa | 377.6495273 | 404.6344846 | 391.142006 | 0.10384926 |
| homeostatic | 9dpa | 37.07589068 | 8.50469216 | 22.79029142 | -2.123542507 |
| homeostatic | 9dpa | 108.9011144 | 99.92296197 | 104.4120382 | -0.123948314 |
| homeostatic | 9dpa | 35.19352188 | 45.59792801 | 40.39572495 | 0.374775651 |
| homeostatic | 9dpa | 458.4706258 | 487.4125156 | 472.9415707 | 0.08561692 |
| homeostatic | 9dpa | 9664.596961 | 8853.319052 | 9258.958006 | -0.126637496 |
| homeostatic | 9dpa | 21.31672027 | 41.58134598 | 31.44903313 | 0.963509092 |
| homeostatic | 9dpa | 21.31672027 | 41.58134598 | 31.44903313 | 0.963509092 |
| homeostatic | 9dpa | 42.54290244 | 13.42243466 | 27.98266855 | -1.666347089 |
| homeostatic | 9dpa | 79.69791378 | 24.23796216 | 51.96793797 | -1.71798724 |
| homeostatic | 9dpa | 107.9688818 | 139.5029306 | 123.7359062 | 0.371715654 |
| homeostatic | 9dpa | 212.9365616 | 272.7873683 | 242.861965 | 0.357680219 |
| homeostatic | 9dpa | 11.43257483 | 72.00804352 | 41.72030917 | 2.655165801 |
| homeostatic | 9dpa | 89.37178834 | 20.55853038 | 54.96515936 | -2.120528152 |
| homeostatic | 9dpa | 40.1537342 | 27.38378339 | 33.7687588 | -0.565067898 |
| homeostatic | 9dpa | 483.6212776 | 533.2716222 | 508.4464499 | 0.140549029 |
| homeostatic | 9dpa | 1864.985348 | 1764.833639 | 1814.909493 | -0.078741506 |
| homeostatic | 9dpa | 411.6547438 | 434.5767221 | 423.1157329 | 0.079143609 |

| | | | | | |
|---|---|---|---|---|---|
| homeostatic | 9dpa | 383.2560367 | 364.4756729 | 373.8658548 | -0.063980655 |
| homeostatic | 9dpa | 35.04452442 | 40.70880368 | 37.87666405 | 0.220734373 |
| homeostatic | 9dpa | 412.1055942 | 343.3077287 | 377.7066614 | -0.265354204 |
| homeostatic | 9dpa | 151.6989575 | 162.3997089 | 157.0493332 | 0.097482838 |
| homeostatic | 9dpa | 27.6270413 | 36.21554179 | 31.92129154 | 0.393874597 |
| homeostatic | 9dpa | 34.30629469 | 44.47233617 | 39.38931543 | 0.366340196 |
| homeostatic | 9dpa | 19.70451137 | 27.34218388 | 23.52334762 | 0.463052306 |
| homeostatic | 9dpa | 54.25412523 | 38.17889764 | 46.21651144 | -0.502157751 |
| homeostatic | 9dpa | 940.5441024 | 998.4497731 | 969.4969377 | 0.084984817 |
| homeostatic | 9dpa | 65.88556533 | 51.6411325 | 58.76334891 | -0.344343411 |
| homeostatic | 9dpa | 116.8617623 | 101.4208231 | 109.1412927 | -0.202735501 |
| homeostatic | 9dpa | 70.72428525 | 108.9899604 | 89.85712283 | 0.623247203 |
| homeostatic | 9dpa | 25.48087008 | 18.20575196 | 21.84331102 | -0.497555024 |
| homeostatic | 9dpa | 802.6067563 | 739.6815951 | 771.1441757 | -0.115271282 |
| homeostatic | 9dpa | 50.59419642 | 33.76993893 | 42.18206767 | -0.577333082 |
| homeostatic | 9dpa | 59.56168703 | 51.44213428 | 55.50191065 | -0.202740756 |
| homeostatic | 9dpa | 6.120701513 | 38.58334697 | 22.35202424 | 2.657582432 |
| homeostatic | 9dpa | 35.081369 | 55.197946 | 45.1396575 | 0.657410029 |
| homeostatic | 9dpa | 35.52480247 | 29.86385964 | 32.69433105 | -0.273066785 |
| homeostatic | 9dpa | 30.25540911 | 13.9074175 | 22.0814133 | -1.124440505 |
| homeostatic | 9dpa | 13.65394628 | 25.82477991 | 19.7393631 | 0.911152818 |
| homeostatic | 9dpa | 106.0068297 | 78.39264778 | 92.19973875 | -0.437416254 |
| homeostatic | 9dpa | 403.7906621 | 529.2691698 | 466.5299159 | 0.39006848 |
| homeostatic | 9dpa | 19.14108944 | 60.62124063 | 39.88116503 | 1.662834883 |
| homeostatic | 9dpa | 24.86648908 | 38.94175852 | 31.9041238 | 0.640194658 |
| homeostatic | 9dpa | 20.48494989 | 65.60550873 | 43.04522931 | 1.679981292 |
| homeostatic | 9dpa | 15.57877973 | 31.18464414 | 23.38171194 | 1.005335407 |
| homeostatic | 9dpa | 81.63292627 | 63.71081922 | 72.67187275 | -0.354091127 |
| homeostatic | 9dpa | 29.47820792 | 9.310958854 | 19.39458339 | -1.663197783 |
| homeostatic | 9dpa | 38.87286735 | 98.25975357 | 68.56631046 | 1.337906999 |
| homeostatic | 9dpa | 12.51082536 | 29.3359465 | 20.92338593 | 1.230805139 |
| homeostatic | 9dpa | 14.82722669 | 27.68278484 | 21.25500577 | 0.894732649 |
| homeostatic | 9dpa | 87.28723222 | 109.7972755 | 98.54225387 | 0.333699756 |
| homeostatic | 9dpa | 76.68057961 | 41.71386619 | 59.1972229 | -0.880978312 |
| homeostatic | 9dpa | 50.07544769 | 72.2105326 | 61.14299015 | 0.523422985 |
| homeostatic | 9dpa | 24.83780664 | 31.71295884 | 28.27538274 | 0.35641919 |
| homeostatic | 9dpa | 34.23553386 | 63.4612963 | 48.84841508 | 0.889429567 |
| homeostatic | 9dpa | 81.59245857 | 32.39207726 | 56.99226792 | -1.335065398 |
| homeostatic | 9dpa | 364.9963558 | 390.6508295 | 377.8235927 | 0.096029211 |
| homeostatic | 9dpa | 74.52038949 | 67.13484421 | 70.82761685 | -0.149473502 |
| homeostatic | 9dpa | 29.07324802 | 44.0838642 | 36.57855611 | 0.598398462 |
| homeostatic | 9dpa | 81.35464563 | 109.9051736 | 95.6299096 | 0.436888156 |
| homeostatic | 9dpa | 94.62661546 | 143.2043447 | 118.9154801 | 0.59488506 |
| homeostatic | 9dpa | 42.66251093 | 22.67425432 | 32.66838263 | -0.909043339 |
| homeostatic | 9dpa | 75.51582852 | 103.6211389 | 89.56848371 | 0.452502146 |

| | | | | | |
|---|---|---|---|---|---|
| homeostatic | 9dpa | 13.18681116 | 57.51189319 | 35.34935218 | 2.125916543 |
| homeostatic | 9dpa | 160.3427621 | 149.2419679 | 154.792365 | -0.107248343 |
| homeostatic | 9dpa | 27.20227676 | 66.94492552 | 47.07360114 | 1.300787892 |
| homeostatic | 9dpa | 273.1924584 | 130.1620628 | 201.6772606 | -1.068325835 |
| homeostatic | 9dpa | 78.7733263 | 41.3162706 | 60.04479845 | -0.928103763 |
| homeostatic | 9dpa | 321.8785587 | 379.0623346 | 350.4704467 | 0.236712069 |
| homeostatic | 9dpa | 50.19430798 | 57.61305359 | 53.90368078 | 0.215862477 |
| homeostatic | 9dpa | 30.56674811 | 13.09450609 | 21.8306271 | -1.219560769 |
| homeostatic | 9dpa | 52.20665772 | 16.04799799 | 34.12732785 | -1.698916349 |
| homeostatic | 9dpa | 29.08119021 | 22.37910609 | 25.73014815 | -0.38859214 |
| homeostatic | 9dpa | 14.69871933 | 91.78901736 | 53.24386835 | 2.642928274 |
| homeostatic | 9dpa | 456.9326331 | 429.3625129 | 443.147573 | -0.086127632 |
| homeostatic | 9dpa | 308.9957297 | 354.9528245 | 331.9742771 | 0.200527091 |
| homeostatic | 9dpa | 25.35611854 | 17.9864943 | 21.67130642 | -0.493870586 |
| homeostatic | 9dpa | 27.61173558 | 43.87336869 | 35.74255214 | 0.669524657 |
| homeostatic | 9dpa | 107.9487382 | 119.7474663 | 113.8481022 | 0.144588227 |
| homeostatic | 9dpa | 28.84849034 | 37.01920868 | 32.93384951 | 0.364650042 |
| homeostatic | 9dpa | 90.92419499 | 111.0851202 | 101.0046576 | 0.289045983 |
| homeostatic | 9dpa | 119.0941859 | 169.0644132 | 144.0792995 | 0.504103563 |
| homeostatic | 9dpa | 14.84939453 | 45.98462515 | 30.41700984 | 1.630566762 |
| homeostatic | 9dpa | 24.22945807 | 16.31557467 | 20.27251637 | -0.575276541 |
| homeostatic | 9dpa | 119.4617871 | 131.6445455 | 125.5531663 | 0.132107888 |
| homeostatic | 9dpa | 37.85577284 | 6.010797295 | 21.93328507 | -2.648187515 |
| homeostatic | 9dpa | 59.49526068 | 13.93824548 | 36.71675308 | -2.093497433 |
| homeostatic | 9dpa | 31.31336299 | 25.39727557 | 28.35531928 | -0.292646872 |
| homeostatic | 9dpa | 738.1928025 | 769.748805 | 753.9708037 | 0.062564331 |
| homeostatic | 9dpa | 13288.02132 | 12776.56042 | 13032.29087 | -0.056299583 |
| homeostatic | 9dpa | 48.55207941 | 20.36449458 | 34.458287 | -1.249594094 |
| homeostatic | 9dpa | 54.27910258 | 68.97013457 | 61.62461857 | 0.347075254 |
| homeostatic | 9dpa | 6.37868952 | 27.68573785 | 17.03221368 | 2.120339594 |
| homeostatic | 9dpa | 493.2147783 | 432.6567706 | 462.9357744 | -0.190504785 |
| homeostatic | 9dpa | 19.91989001 | 40.05534847 | 29.98761924 | 1.007934249 |
| homeostatic | 9dpa | 42.28389783 | 63.17049128 | 52.72719456 | 0.583351527 |
| homeostatic | 9dpa | 50.67411268 | 8.121888547 | 29.39800061 | -2.642614982 |
| homeostatic | 9dpa | 243.6338635 | 212.9091136 | 228.2714886 | -0.198835043 |
| homeostatic | 9dpa | 46.71717014 | 39.09314907 | 42.90515961 | -0.250698419 |
| homeostatic | 9dpa | 1546.701388 | 1635.444408 | 1591.072898 | 0.081558111 |
| homeostatic | 9dpa | 65.48690944 | 131.070044 | 98.27847671 | 1.001557771 |
| homeostatic | 9dpa | 39.22796845 | 60.42801402 | 49.82799123 | 0.626383904 |
| homeostatic | 9dpa | 3849.072045 | 3245.038117 | 3547.055081 | -0.246158889 |
| homeostatic | 9dpa | 84.01169893 | 95.16266772 | 89.58718332 | 0.166951146 |
| homeostatic | 9dpa | 21.56798404 | 38.78677626 | 30.17738015 | 0.847779287 |
| homeostatic | 9dpa | 136.645629 | 53.28712363 | 94.9663763 | -1.359506398 |
| homeostatic | 9dpa | 212.7166696 | 34.26421731 | 123.4904434 | -2.634396294 |
| homeostatic | 9dpa | 96.23082554 | 69.00799087 | 82.61940821 | -0.47531244 |

| | | | | | |
|---|---|---|---|---|---|
| homeostatic | 9dpa | 159.3531966 | 141.5352735 | 150.4442351 | -0.166017732 |
| homeostatic | 9dpa | 32.79505385 | 26.9139952 | 29.85452452 | -0.285891272 |
| homeostatic | 9dpa | 64.96064705 | 53.36002882 | 59.16033793 | -0.287722824 |
| homeostatic | 9dpa | 26.88698782 | 32.7568445 | 29.82191616 | 0.271338504 |
| homeostatic | 9dpa | 182.9058894 | 144.8682306 | 163.88706 | -0.332101067 |
| homeostatic | 9dpa | 27.38581205 | 38.15533593 | 32.77057399 | 0.47349478 |
| homeostatic | 9dpa | 67.96941893 | 78.27377272 | 73.12159582 | 0.210551442 |
| homeostatic | 9dpa | 145.0211243 | 199.9860516 | 172.5035879 | 0.461488683 |
| homeostatic | 9dpa | 46.27681946 | 150.1957828 | 98.23630113 | 1.698924711 |
| homeostatic | 9dpa | 76.62365922 | 66.40050054 | 71.51207988 | -0.205567396 |
| homeostatic | 9dpa | 12.96659308 | 55.76698109 | 34.36678709 | 2.104020668 |
| homeostatic | 9dpa | 42.60257075 | 22.87976016 | 32.74116545 | -0.896951286 |
| homeostatic | 9dpa | 40.27500738 | 58.09022202 | 49.1826147 | 0.531618738 |
| homeostatic | 9dpa | 46.88518034 | 11.00153549 | 28.94335791 | -2.096820313 |
| homeostatic | 9dpa | 203.0099805 | 187.2172691 | 195.1136248 | -0.115171046 |
| homeostatic | 9dpa | 3444.568635 | 3314.684446 | 3379.62654 | -0.055295116 |
| homeostatic | 9dpa | 22.75738367 | 43.15496655 | 32.95617511 | 0.918057636 |
| homeostatic | 9dpa | 119.7749698 | 152.1658274 | 135.9703986 | 0.343515571 |
| homeostatic | 9dpa | 298.5697393 | 323.6141894 | 311.0919644 | 0.112724615 |
| homeostatic | 9dpa | 22336.33616 | 20454.26747 | 21395.30182 | -0.127060394 |
| homeostatic | 9dpa | 1088.419926 | 995.8855366 | 1042.152731 | -0.126626694 |
| homeostatic | 9dpa | 28.97833623 | 6.678663661 | 17.82849995 | -2.107242673 |
| homeostatic | 9dpa | 38.10694431 | 19.84493039 | 28.97593735 | -0.940945874 |
| homeostatic | 9dpa | 167.0915303 | 141.8664706 | 154.4790005 | -0.233361385 |
| homeostatic | 9dpa | 46.83706275 | 36.33866598 | 41.58786436 | -0.363940418 |
| homeostatic | 9dpa | 340.8239437 | 296.8453478 | 318.8346458 | -0.197964895 |
| homeostatic | 9dpa | 410.0900502 | 380.2137334 | 395.1518918 | -0.104092435 |
| homeostatic | 9dpa | 106.7767893 | 97.24437709 | 102.0105832 | -0.145356732 |
| homeostatic | 9dpa | 451.7494189 | 411.0450469 | 431.3972329 | -0.131150058 |
| homeostatic | 9dpa | 25.24938092 | 18.64274723 | 21.94606408 | -0.431998904 |
| homeostatic | 9dpa | 27.47953803 | 65.34252656 | 46.41103229 | 1.249247688 |
| homeostatic | 9dpa | 444.2961091 | 464.0658721 | 454.1809906 | 0.058860211 |
| homeostatic | 9dpa | 18.92788642 | 42.50997132 | 30.71892887 | 1.164856382 |
| homeostatic | 9dpa | 44.20762494 | 32.51764239 | 38.36263367 | -0.434453511 |
| homeostatic | 9dpa | 70.48941374 | 22.30607999 | 46.39774686 | -1.660265004 |
| homeostatic | 9dpa | 30.73867046 | 9.449657956 | 20.09416421 | -1.70100658 |
| homeostatic | 9dpa | 1023.583101 | 919.0734957 | 971.3282984 | -0.153822151 |
| homeostatic | 9dpa | 45.63143092 | 25.67079449 | 35.65111271 | -0.824527092 |
| homeostatic | 9dpa | 24.2032076 | 17.05360452 | 20.62840606 | -0.500732806 |
| homeostatic | 9dpa | 92.4227693 | 72.41952827 | 82.42114879 | -0.352755525 |
| homeostatic | 9dpa | 69.43091712 | 56.88387969 | 63.1573984 | -0.295437787 |
| homeostatic | 9dpa | 28.27599446 | 21.53779222 | 24.90689334 | -0.379638381 |
| homeostatic | 9dpa | 4631.049133 | 4968.727862 | 4799.888498 | 0.102008082 |
| homeostatic | 9dpa | 35.56330182 | 18.47290118 | 27.0181015 | -0.945953587 |
| homeostatic | 9dpa | 79.41611486 | 90.92237459 | 85.16924472 | 0.188597946 |

| | | | | | |
|---|---|---|---|---|---|
| homeostatic | 9dpa | 257.83101 | 140.5004762 | 199.1657431 | -0.875213719 |
| homeostatic | 9dpa | 44.57121186 | 18.49552167 | 31.53336676 | -1.272266599 |
| homeostatic | 9dpa | 145.652078 | 159.6670419 | 152.6595599 | 0.131928163 |
| homeostatic | 9dpa | 832.1382916 | 921.6692119 | 876.9037518 | 0.147354152 |
| homeostatic | 9dpa | 1218.770314 | 1104.91179 | 1161.841052 | -0.140636407 |
| homeostatic | 9dpa | 43.2772264 | 18.05189246 | 30.66455943 | -1.261311803 |
| homeostatic | 9dpa | 53.5930341 | 66.17697702 | 59.88500556 | 0.294321791 |
| homeostatic | 9dpa | 324.2873612 | 381.8698963 | 353.0786287 | 0.232775989 |
| homeostatic | 9dpa | 66.72615157 | 75.69880582 | 71.21247869 | 0.169110313 |
| homeostatic | 9dpa | 57.3150507 | 82.53558272 | 69.92531671 | 0.524003444 |
| homeostatic | 9dpa | 51.11611562 | 12.04831389 | 31.58221475 | -2.084604074 |
| homeostatic | 9dpa | 38.80394435 | 51.46666511 | 45.13530473 | 0.401280693 |
| homeostatic | 9dpa | 138.1367832 | 119.5931725 | 128.8649779 | -0.209100943 |
| homeostatic | 9dpa | 47.93040888 | 24.63033996 | 36.28037442 | -0.956502606 |
| homeostatic | 9dpa | 264.6748381 | 240.1504556 | 252.4126468 | -0.143783224 |
| homeostatic | 9dpa | 39.21213828 | 15.74471993 | 27.47842911 | -1.314562253 |
| homeostatic | 9dpa | 48.84670353 | 127.5767454 | 88.21172444 | 1.38347074 |
| homeostatic | 9dpa | 354.8730778 | 337.4846545 | 346.1788662 | -0.071650283 |
| homeostatic | 9dpa | 106.8016758 | 58.41290463 | 82.60729022 | -0.869471924 |
| homeostatic | 9dpa | 8.568968645 | 53.12655664 | 30.84776264 | 2.629826615 |
| homeostatic | 9dpa | 103.5509069 | 88.64106526 | 96.0959861 | -0.225908487 |
| homeostatic | 9dpa | 90.05304105 | 80.97257522 | 85.51280813 | -0.163527844 |
| homeostatic | 9dpa | 37.17852464 | 44.30425902 | 40.74139183 | 0.268663399 |
| homeostatic | 9dpa | 293.3798775 | 314.3591753 | 303.8695264 | 0.10155941 |
| homeostatic | 9dpa | 110.2932886 | 124.003543 | 117.1484158 | 0.170668287 |
| homeostatic | 9dpa | 63.21292531 | 47.20208999 | 55.20750765 | -0.430814789 |
| homeostatic | 9dpa | 237.3992258 | 203.1375904 | 220.2684081 | -0.219911891 |
| homeostatic | 9dpa | 33.79372828 | 63.7486267 | 48.77117749 | 0.919115234 |
| homeostatic | 9dpa | 86.05302634 | 102.5387576 | 94.29589197 | 0.253656828 |
| homeostatic | 9dpa | 28.3324657 | 4.583973121 | 16.45821941 | -2.635624362 |
| homeostatic | 9dpa | 1175.725396 | 1133.989397 | 1154.857397 | -0.051622582 |
| homeostatic | 9dpa | 122.4412909 | 102.9777271 | 112.709509 | -0.241531235 |
| homeostatic | 9dpa | 30.60170547 | 13.11864253 | 21.860174 | -1.219679551 |
| homeostatic | 9dpa | 145.6995313 | 110.8251127 | 128.262322 | -0.393894272 |
| homeostatic | 9dpa | 37.7721319 | 51.10711331 | 44.4396226 | 0.440753117 |
| homeostatic | 9dpa | 73.09391429 | 109.038467 | 91.06619064 | 0.576849905 |
| homeostatic | 9dpa | 178.2047586 | 126.9242576 | 152.5645081 | -0.489152188 |
| homeostatic | 9dpa | 960.7795139 | 1013.248232 | 987.0138729 | 0.074171093 |
| homeostatic | 9dpa | 344.0046658 | 211.6313775 | 277.8180217 | -0.700638427 |
| homeostatic | 9dpa | 71.65143214 | 62.64447619 | 67.14795417 | -0.185202363 |
| homeostatic | 9dpa | 51.85455152 | 41.6609452 | 46.75774836 | -0.319022283 |
| homeostatic | 9dpa | 49.11783528 | 42.66659261 | 45.89221395 | -0.206867275 |
| homeostatic | 9dpa | 431.4205851 | 332.2630216 | 381.8418034 | -0.37592733 |
| homeostatic | 9dpa | 161.3356733 | 140.2341771 | 150.7849252 | -0.209308548 |
| homeostatic | 9dpa | 119.4641722 | 151.6754236 | 135.5697979 | 0.346911323 |

| | | | | | |
|---|---|---|---|---|---|
| homeostatic | 9dpa | 43.2884937 | 35.50049964 | 39.39449667 | -0.290678991 |
| homeostatic | 9dpa | 1630.994804 | 1258.419563 | 1444.707184 | -0.374596248 |
| homeostatic | 9dpa | 14.47296235 | 44.70000532 | 29.58648384 | 1.626706383 |
| homeostatic | 9dpa | 24821.48417 | 26627.60132 | 25724.54275 | 0.101352063 |
| homeostatic | 9dpa | 405.7564436 | 307.8752174 | 356.8158305 | -0.397972108 |
| homeostatic | 9dpa | 1117.960349 | 1084.027378 | 1100.993864 | -0.048011943 |
| homeostatic | 9dpa | 6.37868952 | 39.37653819 | 22.87761385 | 2.627146994 |
| homeostatic | 9dpa | 27.01252089 | 34.66196679 | 30.83724384 | 0.363459731 |
| homeostatic | 9dpa | 40.75003347 | 22.41323675 | 31.58163511 | -0.871588637 |
| homeostatic | 9dpa | 273.3990657 | 404.9971911 | 339.1981284 | 0.566629423 |
| homeostatic | 9dpa | 80.6484961 | 44.58608618 | 62.61729114 | -0.853066784 |
| homeostatic | 9dpa | 123.2554443 | 28.55128715 | 75.90336574 | -2.107701082 |
| homeostatic | 9dpa | 49.18352843 | 34.40961277 | 41.7965706 | -0.512995276 |
| homeostatic | 9dpa | 357.7826685 | 382.5105768 | 370.1466226 | 0.098494858 |
| homeostatic | 9dpa | 179.8521668 | 163.2461422 | 171.5491545 | -0.144408601 |
| homeostatic | 9dpa | 17.52746342 | 73.68191029 | 45.60468686 | 2.072665734 |
| homeostatic | 9dpa | 50.17232175 | 29.05331281 | 39.61281728 | -0.789271254 |
| homeostatic | 9dpa | 46.63409042 | 110.912841 | 78.77346572 | 1.249151431 |
| homeostatic | 9dpa | 199.5646554 | 177.0631964 | 188.3139259 | -0.167637166 |
| homeostatic | 9dpa | 4.834490158 | 22.21824215 | 13.52636615 | 2.201577366 |
| homeostatic | 9dpa | 4.834490158 | 22.21824215 | 13.52636615 | 2.201577366 |
| homeostatic | 9dpa | 4.834490158 | 22.21824215 | 13.52636615 | 2.201577366 |
| homeostatic | 9dpa | 13.01178036 | 39.87738119 | 26.44458077 | 1.616740988 |
| homeostatic | 9dpa | 22.7407532 | 28.29801852 | 25.51938586 | 0.331583004 |
| homeostatic | 9dpa | 41.94349471 | 36.59377666 | 39.26863569 | -0.205936736 |
| homeostatic | 9dpa | 179.8127474 | 202.8761905 | 191.344469 | 0.173431241 |
| homeostatic | 9dpa | 39.29071026 | 6.344730478 | 22.81772037 | -2.623786313 |
| homeostatic | 9dpa | 1318.608526 | 1460.651836 | 1389.630181 | 0.147373813 |
| homeostatic | 9dpa | 1459.110097 | 1365.945968 | 1412.528033 | -0.09346362 |
| homeostatic | 9dpa | 161.1062991 | 96.29280159 | 128.6995504 | -0.742349277 |
| homeostatic | 9dpa | 27.83932878 | 40.02873144 | 33.93403011 | 0.52610548 |
| homeostatic | 9dpa | 128.6162155 | 143.3821791 | 135.9991973 | 0.153513785 |
| homeostatic | 9dpa | 34.25672714 | 48.7576674 | 41.50719727 | 0.517863155 |
| homeostatic | 9dpa | 51.82570583 | 60.54022188 | 56.18296385 | 0.213524329 |
| homeostatic | 9dpa | 59.27776311 | 41.72113398 | 50.49944855 | -0.500576431 |
| homeostatic | 9dpa | 33.75909266 | 26.876157 | 30.31762483 | -0.344625181 |
| homeostatic | 9dpa | 51.26984878 | 81.00412137 | 66.13698507 | 0.659160757 |
| homeostatic | 9dpa | 3277.281803 | 3703.502485 | 3490.392144 | 0.176391242 |
| homeostatic | 9dpa | 91.02745907 | 70.48270296 | 80.75508102 | -0.367845646 |
| homeostatic | 9dpa | 13.75544967 | 57.83044645 | 35.79294806 | 2.069462851 |
| homeostatic | 9dpa | 158.2036952 | 174.1720609 | 166.1878781 | 0.131331134 |
| homeostatic | 9dpa | 158.0228544 | 148.5246838 | 153.2737691 | -0.092302288 |
| homeostatic | 9dpa | 220.8457128 | 200.7313682 | 210.7885405 | -0.136395334 |
| homeostatic | 9dpa | 95.28623284 | 112.354865 | 103.8205489 | 0.235832453 |
| homeostatic | 9dpa | 52.23159327 | 46.5538625 | 49.39272788 | -0.175781171 |

| | | | | | |
|---|---|---|---|---|---|
| homeostatic | 9dpa | 54.34937512 | 41.28703218 | 47.81820365 | -0.393880375 |
| homeostatic | 9dpa | 146.6495975 | 133.887207 | 140.2684023 | -0.120775082 |
| homeostatic | 9dpa | 393.8943923 | 328.2569121 | 361.0756522 | -0.26367427 |
| homeostatic | 9dpa | 49.18197932 | 54.66541268 | 51.923696 | 0.161370318 |
| homeostatic | 9dpa | 84.48575874 | 76.74643649 | 80.61609762 | -0.151940591 |
| homeostatic | 9dpa | 146.1734618 | 123.4010171 | 134.7872395 | -0.247764599 |
| homeostatic | 9dpa | 9.181052269 | 39.00618262 | 24.09361744 | 2.08823506 |
| homeostatic | 9dpa | 20.19023376 | 39.68564895 | 29.93794136 | 0.969929307 |
| homeostatic | 9dpa | 403.9024777 | 359.1756778 | 381.5390777 | -0.16811092 |
| homeostatic | 9dpa | 31.93278913 | 13.37283405 | 22.65281159 | -1.253648775 |
| homeostatic | 9dpa | 91.01741036 | 21.39187456 | 56.20464246 | -2.091919779 |
| homeostatic | 9dpa | 11.43725626 | 36.48681018 | 23.96203322 | 1.67087233 |
| homeostatic | 9dpa | 304.9867536 | 325.392692 | 315.1897228 | 0.092168568 |
| homeostatic | 9dpa | 10.53870442 | 44.10601446 | 27.32235944 | 2.066671626 |
| homeostatic | 9dpa | 40.19313484 | 47.97970103 | 44.08641794 | 0.234154314 |
| homeostatic | 9dpa | 130.0715103 | 94.45902849 | 112.2652694 | -0.462895479 |
| homeostatic | 9dpa | 456.7030086 | 419.9955726 | 438.3492906 | -0.1192451 |
| homeostatic | 9dpa | 350.4979883 | 332.9232521 | 341.7106202 | -0.07185918 |
| homeostatic | 9dpa | 16.72673349 | 2.671465465 | 9.699099478 | -2.631784517 |
| homeostatic | 9dpa | 22.40632694 | 42.23308736 | 32.31970715 | 0.91093921 |
| homeostatic | 9dpa | 9.353924863 | 38.8765291 | 24.11522698 | 2.055577363 |
| homeostatic | 9dpa | 82.1885483 | 68.17610375 | 75.18232603 | -0.266788147 |
| homeostatic | 9dpa | 265.7274201 | 193.6413048 | 229.6843625 | -0.455811281 |
| homeostatic | 9dpa | 219.1758531 | 320.6168494 | 269.8963512 | 0.548505011 |
| homeostatic | 9dpa | 97.89084826 | 112.4215887 | 105.1562185 | 0.210231331 |
| homeostatic | 9dpa | 56.36993539 | 70.57742399 | 63.47367969 | 0.316578771 |
| homeostatic | 9dpa | 46.47446619 | 31.50250958 | 38.98848789 | -0.548734053 |
| homeostatic | 9dpa | 32.02560093 | 21.29925328 | 26.66242711 | -0.58937246 |
| homeostatic | 9dpa | 47.07625619 | 53.61291173 | 50.34458396 | 0.187865338 |
| homeostatic | 9dpa | 342.1896296 | 306.5732231 | 324.3814263 | -0.152994059 |
| homeostatic | 9dpa | 564.26342 | 602.5037831 | 583.3836015 | 0.090805954 |
| homeostatic | 9dpa | 14.65332959 | 28.11290199 | 21.38311579 | 0.944256659 |
| homeostatic | 9dpa | 27.34436571 | 20.38505817 | 23.86471194 | -0.447873331 |
| homeostatic | 9dpa | 11534.64072 | 10210.84304 | 10872.74188 | -0.175790367 |
| homeostatic | 9dpa | 126.9077971 | 102.3116212 | 114.6097091 | -0.316788324 |
| homeostatic | 9dpa | 65.2843282 | 56.51644318 | 60.90038569 | -0.215050023 |
| homeostatic | 9dpa | 1040.999649 | 1085.636846 | 1063.318248 | 0.061010059 |
| homeostatic | 9dpa | 1352.749196 | 1183.58665 | 1268.167923 | -0.192488416 |
| homeostatic | 9dpa | 28.68182455 | 8.898445343 | 18.79013495 | -1.686075853 |
| homeostatic | 9dpa | 71.78423042 | 55.75043808 | 63.76733425 | -0.364898095 |
| homeostatic | 9dpa | 10.81603875 | 44.80943836 | 27.81273855 | 2.052282847 |
| homeostatic | 9dpa | 624.1046583 | 201.147926 | 412.6262921 | -1.633290272 |
| homeostatic | 9dpa | 326.7223181 | 307.2588551 | 316.9905866 | -0.082665581 |
| homeostatic | 9dpa | 198.9725369 | 233.5610662 | 216.2668016 | 0.228598318 |
| homeostatic | 9dpa | 30.91734393 | 37.9832054 | 34.45027467 | 0.295476506 |

| | | | | | |
|---|---|---|---|---|---|
| homeostatic | 9dpa | 275.6792297 | 295.169142 | 285.4241858 | 0.105219372 |
| homeostatic | 9dpa | 46.40610882 | 11.01979504 | 28.71295193 | -2.068221879 |
| homeostatic | 9dpa | 133.9560565 | 101.0801019 | 117.5180792 | -0.402589479 |
| homeostatic | 9dpa | 73.71330636 | 139.5859395 | 106.6496229 | 0.921363678 |
| homeostatic | 9dpa | 15.5770258 | 36.28371586 | 25.93037083 | 1.218008558 |
| homeostatic | 9dpa | 76075.42977 | 84740.84279 | 80408.13628 | 0.155627569 |
| homeostatic | 9dpa | 1192.77854 | 1350.852579 | 1271.815559 | 0.179882514 |
| homeostatic | 9dpa | 25.75600069 | 49.15609612 | 37.45604841 | 0.929352136 |
| homeostatic | 9dpa | 5965.093318 | 6177.610136 | 6071.351727 | 0.050891578 |
| homeostatic | 9dpa | 32.79228332 | 107.0378445 | 69.91506389 | 1.707062863 |
| homeostatic | 9dpa | 117.8371312 | 81.68831841 | 99.76272481 | -0.523825418 |
| homeostatic | 9dpa | 47.09483299 | 11.18676163 | 29.14079731 | -2.067737025 |
| homeostatic | 9dpa | 75.93217989 | 51.33607461 | 63.63412725 | -0.566734455 |
| homeostatic | 9dpa | 33.31942073 | 26.24178956 | 29.78060514 | -0.360415649 |
| homeostatic | 9dpa | 51.36957103 | 69.46995026 | 60.41976065 | 0.434574847 |
| homeostatic | 9dpa | 38.83731692 | 76.11082445 | 57.47407068 | 0.970501093 |
| homeostatic | 9dpa | 74.96193663 | 65.25206345 | 70.10700004 | -0.204924476 |
| homeostatic | 9dpa | 47.56822831 | 69.80132253 | 58.68477542 | 0.557739835 |
| homeostatic | 9dpa | 28.47184492 | 73.18758791 | 50.82971642 | 1.363263484 |
| homeostatic | 9dpa | 23.88944476 | 54.71548022 | 39.30246249 | 1.198085856 |
| homeostatic | 9dpa | 21.44226864 | 27.35251477 | 24.39739171 | 0.361958038 |
| homeostatic | 9dpa | 43.73656745 | 37.35849268 | 40.54753006 | -0.212898149 |
| homeostatic | 9dpa | 173.1798727 | 211.1995377 | 192.1897052 | 0.288082541 |
| homeostatic | 9dpa | 102.3781938 | 146.4514846 | 124.4148392 | 0.515749481 |
| homeostatic | 9dpa | 7.990785912 | 25.10155756 | 16.54617174 | 1.646500965 |
| homeostatic | 9dpa | 63.089149 | 99.22197779 | 81.1555634 | 0.653831781 |
| homeostatic | 9dpa | 56.79138964 | 40.16882711 | 48.48010838 | -0.493375293 |
| homeostatic | 9dpa | 658.506631 | 590.8375705 | 624.6721007 | -0.158132576 |
| homeostatic | 9dpa | 26.01700963 | 11.10101054 | 18.55901008 | -1.223755857 |
| homeostatic | 9dpa | 13.25139356 | 54.54251932 | 33.89695644 | 2.041455833 |
| homeostatic | 9dpa | 98.22409524 | 187.6602972 | 142.9421962 | 0.935188207 |
| homeostatic | 9dpa | 52.19879364 | 60.516186 | 56.35748982 | 0.221111142 |
| homeostatic | 9dpa | 122.4847849 | 107.1177301 | 114.8012575 | -0.191941908 |
| homeostatic | 9dpa | 72.89252565 | 29.69037072 | 51.29144818 | -1.29519902 |
| homeostatic | 9dpa | 24.4888669 | 15.8714358 | 20.18015135 | -0.608436364 |
| homeostatic | 9dpa | 520.4908468 | 552.0878104 | 536.2893286 | 0.089142043 |
| homeostatic | 9dpa | 283.2614743 | 203.773262 | 243.5173681 | -0.475855147 |
| homeostatic | 9dpa | 247.998539 | 265.2656864 | 256.6321127 | 0.093049913 |
| homeostatic | 9dpa | 11.73284217 | 35.98856621 | 23.86070419 | 1.618732196 |
| homeostatic | 9dpa | 27628.86638 | 30762.22413 | 29195.54526 | 0.155031755 |
| homeostatic | 9dpa | 54.8965662 | 39.85140018 | 47.37398319 | -0.474221405 |
| homeostatic | 9dpa | 106.5372319 | 200.1602855 | 153.3487587 | 0.910129934 |
| homeostatic | 9dpa | 603.104596 | 578.9447662 | 591.0246811 | -0.062662793 |
| homeostatic | 9dpa | 157.3309587 | 126.5595518 | 141.9452553 | -0.312588104 |
| homeostatic | 9dpa | 1436.464398 | 1533.928239 | 1485.196319 | 0.095155992 |

| | | | | | |
|---|---|---|---|---|---|
| homeostatic | 9dpa | 26.49474078 | 48.94439374 | 37.71956726 | 0.885829195 |
| homeostatic | 9dpa | 100.9791865 | 121.1242529 | 111.0517197 | 0.2649129 |
| homeostatic | 9dpa | 117.148592 | 103.4352478 | 110.2919199 | -0.178290176 |
| homeostatic | 9dpa | 88.77369922 | 28.11273242 | 58.44321582 | -1.658814071 |
| homeostatic | 9dpa | 39.73653172 | 46.47681554 | 43.10667363 | 0.244736943 |
| homeostatic | 9dpa | 68.28852449 | 16.06441852 | 42.17647151 | -2.087531628 |
| homeostatic | 9dpa | 139.9412323 | 101.7875686 | 120.8644005 | -0.457585669 |
| homeostatic | 9dpa | 666.6574344 | 576.0155856 | 621.33651 | -0.212332142 |
| homeostatic | 9dpa | 66.84739784 | 37.32195885 | 52.08467835 | -0.841602668 |
| homeostatic | 9dpa | 193.7461371 | 79.66814956 | 136.7071433 | -1.28266636 |
| homeostatic | 9dpa | 93.76848536 | 71.10129986 | 82.43489261 | -0.400474812 |
| homeostatic | 9dpa | 62.51062576 | 15.02699324 | 38.7688095 | -2.051857228 |
| homeostatic | 9dpa | 9.490877841 | 22.82910883 | 16.15999334 | 1.264285638 |
| homeostatic | 9dpa | 43.18351049 | 37.06813101 | 40.12582075 | -0.206118821 |
| homeostatic | 9dpa | 34.31862459 | 39.97709164 | 37.14785811 | 0.237828955 |
| homeostatic | 9dpa | 24.20498778 | 11.95488347 | 18.07993563 | -1.008534037 |
| homeostatic | 9dpa | 2172.287354 | 2298.919165 | 2235.603259 | 0.082504793 |
| homeostatic | 9dpa | 152.6104778 | 175.4296195 | 164.0200487 | 0.206462395 |
| homeostatic | 9dpa | 433.170518 | 370.1136773 | 401.6420977 | -0.226763473 |
| homeostatic | 9dpa | 535.3917107 | 665.6863145 | 600.5390126 | 0.314167509 |
| homeostatic | 9dpa | 494.5101085 | 541.5599171 | 518.0350128 | 0.128340976 |
| homeostatic | 9dpa | 51.80750822 | 20.73392587 | 36.27071705 | -1.319847933 |
| homeostatic | 9dpa | 174.006108 | 131.9676137 | 152.9868609 | -0.396742237 |
| homeostatic | 9dpa | 89.88094444 | 117.1661107 | 103.5235276 | 0.378942954 |
| homeostatic | 9dpa | 47.01811617 | 283.0846859 | 165.051401 | 2.590072763 |
| homeostatic | 9dpa | 34.95090242 | 11.1881445 | 23.06952346 | -1.648211096 |
| homeostatic | 9dpa | 42.92361771 | 63.98974215 | 53.45667993 | 0.571472623 |
| homeostatic | 9dpa | 90.15620776 | 78.03239251 | 84.09430013 | -0.205891129 |
| homeostatic | 9dpa | 283.8521521 | 308.8520642 | 296.3521081 | 0.118266172 |
| homeostatic | 9dpa | 3074.016903 | 2819.244125 | 2946.630514 | -0.125059348 |
| homeostatic | 9dpa | 1372.797145 | 1241.692369 | 1307.244757 | -0.144519837 |
| homeostatic | 9dpa | 183.1822431 | 172.1571529 | 177.669698 | -0.100905113 |
| homeostatic | 9dpa | 186.8061659 | 165.5521571 | 176.1791615 | -0.167336359 |
| homeostatic | 9dpa | 37.58642146 | 55.7973314 | 46.69187643 | 0.565799037 |
| homeostatic | 9dpa | 54.11504584 | 60.66857962 | 57.39181273 | 0.160906813 |
| homeostatic | 9dpa | 78.24642655 | 60.9535807 | 69.60000362 | -0.351616113 |
| homeostatic | 9dpa | 3412.62212 | 3166.050862 | 3289.336491 | -0.107902239 |
| homeostatic | 9dpa | 38.9130404 | 16.41249039 | 27.66276539 | -1.23724301 |
| homeostatic | 9dpa | 730.4614527 | 672.9855349 | 701.7234938 | -0.115476773 |
| homeostatic | 9dpa | 53.28488521 | 47.18976473 | 50.23732497 | -0.197152503 |
| homeostatic | 9dpa | 54.98485878 | 46.73014362 | 50.8575012 | -0.219225773 |
| homeostatic | 9dpa | 14.71463938 | 28.13816457 | 21.42640198 | 0.933163143 |
| homeostatic | 9dpa | 16.48640899 | 49.62803712 | 33.05722305 | 1.588401353 |
| homeostatic | 9dpa | 111.6250133 | 102.5506312 | 107.0878223 | -0.118160656 |
| homeostatic | 9dpa | 68.87662931 | 56.1784822 | 62.52755576 | -0.292169037 |

| | | | | | |
|---|---|---|---|---|---|
| homeostatic | 9dpa | 249.6437523 | 295.5325918 | 272.5881721 | 0.245954663 |
| homeostatic | 9dpa | 32.91014842 | 17.94766904 | 25.42890873 | -0.882791193 |
| homeostatic | 9dpa | 63.53611859 | 53.16634182 | 58.3512302 | -0.268089249 |
| homeostatic | 9dpa | 35.76697897 | 5.906036222 | 20.8365076 | -2.598301882 |
| homeostatic | 9dpa | 262.8923111 | 159.6173136 | 211.2548124 | -0.71917205 |
| homeostatic | 9dpa | 553.0572015 | 493.8969951 | 523.4770983 | -0.161470842 |
| homeostatic | 9dpa | 495.0681932 | 529.1093281 | 512.0887607 | 0.099010816 |
| homeostatic | 9dpa | 725.3925081 | 669.6385258 | 697.515517 | -0.111785807 |
| homeostatic | 9dpa | 156.44959 | 167.4767152 | 161.9631526 | 0.104242003 |
| homeostatic | 9dpa | 177.5088156 | 164.1412456 | 170.8250306 | -0.110871642 |
| homeostatic | 9dpa | 1126.859702 | 986.7000654 | 1056.779884 | -0.191395538 |
| homeostatic | 9dpa | 259.95351 | 243.7452547 | 251.8493823 | -0.093501064 |
| homeostatic | 9dpa | 32.24349455 | 42.83054083 | 37.53701769 | 0.399056269 |
| homeostatic | 9dpa | 18.30479177 | 38.03642941 | 28.17061059 | 1.053155901 |
| homeostatic | 9dpa | 57.35397464 | 69.14837556 | 63.2511751 | 0.277385154 |
| homeostatic | 9dpa | 63.39364296 | 75.26233621 | 69.32798959 | 0.243721715 |
| homeostatic | 9dpa | 68.32819555 | 33.70051627 | 51.01435591 | -1.024021813 |
| homeostatic | 9dpa | 48.26718633 | 27.3701703 | 37.81867832 | -0.816353929 |
| homeostatic | 9dpa | 48.73576024 | 66.9586628 | 57.84721152 | 0.458518438 |
| homeostatic | 9dpa | 21.11874204 | 36.99169232 | 29.05521718 | 0.809621849 |
| homeostatic | 9dpa | 91.05684244 | 21.57376645 | 56.31530444 | -2.07802534 |
| homeostatic | 9dpa | 435.2757068 | 492.582648 | 463.9291774 | 0.178414893 |
| homeostatic | 9dpa | 109.5172969 | 75.22109731 | 92.36919709 | -0.537872734 |
| homeostatic | 9dpa | 1084.079696 | 999.2723033 | 1041.676 | -0.119529907 |
| homeostatic | 9dpa | 44.29903081 | 105.8958528 | 75.09744179 | 1.256846339 |
| homeostatic | 9dpa | 33.37814384 | 25.20139021 | 29.28976703 | -0.394047791 |
| homeostatic | 9dpa | 26.73792972 | 51.38302691 | 39.06047832 | 0.94451023 |
| homeostatic | 9dpa | 61.2914091 | 87.81738669 | 74.55439789 | 0.523573514 |
| homeostatic | 9dpa | 49.46427477 | 21.44562457 | 35.45494967 | -1.199208961 |
| homeostatic | 9dpa | 301.3220014 | 268.9840516 | 285.1530265 | -0.164886036 |
| homeostatic | 9dpa | 148.5824235 | 175.2880674 | 161.9352454 | 0.241364968 |
| homeostatic | 9dpa | 93.82643654 | 47.52166819 | 70.67405237 | -0.98561747 |
| homeostatic | 9dpa | 36.84653276 | 31.81989509 | 34.33321393 | -0.21456031 |
| homeostatic | 9dpa | 453.9155714 | 430.7821052 | 442.3488383 | -0.076758806 |
| homeostatic | 9dpa | 28.75564527 | 52.11713407 | 40.43638967 | 0.854497499 |
| homeostatic | 9dpa | 31.76303459 | 99.24720305 | 65.50511882 | 1.644227404 |
| homeostatic | 9dpa | 31.78838578 | 25.23091977 | 28.50965278 | -0.341989094 |
| homeostatic | 9dpa | 651.8405394 | 595.9941603 | 623.9173499 | -0.130678043 |
| homeostatic | 9dpa | 59.41759053 | 46.55928121 | 52.98843587 | -0.345687791 |
| homeostatic | 9dpa | 58.4289359 | 50.12319846 | 54.27606718 | -0.208924787 |
| homeostatic | 9dpa | 131.79042 | 94.73154438 | 113.2609822 | -0.474353165 |
| homeostatic | 9dpa | 373.219965 | 174.95621 | 274.0880875 | -1.092086962 |
| homeostatic | 9dpa | 72.72612989 | 80.4870909 | 76.6066104 | 0.153267118 |
| homeostatic | 9dpa | 25.56378524 | 6.010797295 | 15.78729127 | -2.077665329 |
| homeostatic | 9dpa | 90.47365973 | 74.4063177 | 82.43998872 | -0.278356737 |

| | | | | | |
|---|---|---|---|---|---|
| homeostatic | 9dpa | 91.59478832 | 62.88658522 | 77.24068677 | -0.543222714 |
| homeostatic | 9dpa | 77.76845048 | 70.70625037 | 74.23735042 | -0.153863351 |
| homeostatic | 9dpa | 45.42306822 | 73.40414135 | 59.41360479 | 0.690104097 |
| homeostatic | 9dpa | 3293.376544 | 3572.541087 | 3432.958816 | 0.11770735 |
| homeostatic | 9dpa | 23333.08535 | 25813.41066 | 24573.24801 | 0.145765384 |
| homeostatic | 9dpa | 31.27600322 | 24.06856381 | 27.67228352 | -0.370471841 |
| homeostatic | 9dpa | 346.8408322 | 392.9369776 | 369.8889049 | 0.181488755 |
| homeostatic | 9dpa | 68.8807084 | 55.03523283 | 61.95797062 | -0.320763886 |
| homeostatic | 9dpa | 73.17714926 | 86.89117886 | 80.03416406 | 0.242164091 |
| homeostatic | 9dpa | 44.35354366 | 59.28469127 | 51.81911747 | 0.417257886 |
| homeostatic | 9dpa | 57.08995703 | 37.39635748 | 47.24315725 | -0.611403472 |
| homeostatic | 9dpa | 35.79808943 | 62.55941385 | 49.17875164 | 0.803306863 |
| homeostatic | 9dpa | 451.487137 | 489.3174402 | 470.4022886 | 0.118428883 |
| homeostatic | 9dpa | 8.117970295 | 48.80374729 | 28.46085879 | 2.58544011 |
| homeostatic | 9dpa | 50.55472691 | 35.75462396 | 43.15467544 | -0.498323341 |
| homeostatic | 9dpa | 191.3366151 | 154.6894978 | 173.0130565 | -0.307137943 |
| homeostatic | 9dpa | 451.3761928 | 423.2180338 | 437.2971133 | -0.096215908 |
| homeostatic | 9dpa | 43.24901041 | 101.7458654 | 72.49743791 | 1.233238108 |
| homeostatic | 9dpa | 162.4827151 | 143.0941568 | 152.7884359 | -0.180317312 |
| homeostatic | 9dpa | 10.87082524 | 32.45471417 | 21.66276971 | 1.577779955 |
| homeostatic | 9dpa | 2452.009183 | 2137.229052 | 2294.619117 | -0.198579742 |
| homeostatic | 9dpa | 17.95490766 | 34.65011782 | 26.30251274 | 0.948036688 |
| homeostatic | 9dpa | 68.4958501 | 61.57260553 | 65.03422782 | -0.158462085 |
| homeostatic | 9dpa | 28.90832391 | 51.68475237 | 40.29653814 | 0.841679447 |
| homeostatic | 9dpa | 216.3971326 | 111.329606 | 163.8633693 | -0.957455208 |
| homeostatic | 9dpa | 27.11827363 | 36.05081315 | 31.58454339 | 0.406545358 |
| homeostatic | 9dpa | 36.7563655 | 112.4708307 | 74.61359808 | 1.612299587 |
| homeostatic | 9dpa | 42.82140356 | 103.6276333 | 73.22451845 | 1.274137194 |
| homeostatic | 9dpa | 45.94465367 | 14.78509715 | 30.36487541 | -1.639283868 |
| homeostatic | 9dpa | 48.1740618 | 58.43254464 | 53.30330322 | 0.279170064 |
| homeostatic | 9dpa | 2884.923656 | 3114.59793 | 2999.760793 | 0.11050144 |
| homeostatic | 9dpa | 3262.166696 | 3471.086464 | 3366.62658 | 0.090411643 |
| homeostatic | 9dpa | 233.2356823 | 188.4968131 | 210.8662477 | -0.308671536 |
| homeostatic | 9dpa | 33.83632428 | 45.89458726 | 39.86545577 | 0.430661255 |
| homeostatic | 9dpa | 116.138417 | 104.4483562 | 110.2933866 | -0.160009229 |
| homeostatic | 9dpa | 179.053629 | 147.3150376 | 163.1843333 | -0.278812055 |
| homeostatic | 9dpa | 29.62076207 | 176.3236924 | 102.9722272 | 2.573657493 |
| homeostatic | 9dpa | 63.00329603 | 81.07197712 | 72.03763657 | 0.36738248 |
| homeostatic | 9dpa | 90.71597623 | 38.55608591 | 64.63603107 | -1.232429084 |
| homeostatic | 9dpa | 42.04442468 | 35.23128816 | 38.63785642 | -0.2722071 |
| homeostatic | 9dpa | 172.4432602 | 148.3634333 | 160.4033468 | -0.211537393 |
| homeostatic | 9dpa | 160.9472484 | 201.9043228 | 181.4257856 | 0.32899058 |
| homeostatic | 9dpa | 60.34370245 | 78.50959166 | 69.42664705 | 0.378636519 |
| homeostatic | 9dpa | 93.52140035 | 174.0570176 | 133.789209 | 0.896834 |
| homeostatic | 9dpa | 10.87947631 | 25.64520983 | 18.26234307 | 1.231907822 |

| | | | | | |
|---|---|---|---|---|---|
| homeostatic | 9dpa | 36.04313256 | 11.69576254 | 23.86944755 | -1.628904479 |
| homeostatic | 9dpa | 57.34869507 | 14.02519369 | 35.68694438 | -2.026889996 |
| homeostatic | 9dpa | 94.66148205 | 82.73527757 | 88.69837981 | -0.178927135 |
| homeostatic | 9dpa | 12.90931206 | 23.97454496 | 18.44192851 | 0.895894549 |
| homeostatic | 9dpa | 65.56450925 | 21.06614842 | 43.31532883 | -1.638937081 |
| homeostatic | 9dpa | 25.47875897 | 46.25507139 | 35.86691518 | 0.859744808 |
| homeostatic | 9dpa | 50.31812191 | 57.632152 | 53.97513695 | 0.195763804 |
| homeostatic | 9dpa | 8.597364135 | 51.28288336 | 29.94012375 | 2.57733344 |
| homeostatic | 9dpa | 110.6981217 | 59.48164699 | 85.08988432 | -0.894146157 |
| homeostatic | 9dpa | 39.11172905 | 32.6662221 | 35.88897558 | -0.253461773 |
| homeostatic | 9dpa | 30.15629765 | 37.57745668 | 33.86687717 | 0.323223329 |
| homeostatic | 9dpa | 74.23136625 | 17.46456812 | 45.84796719 | -2.089177834 |
| homeostatic | 9dpa | 126.2234629 | 163.1075023 | 144.6654826 | 0.371338828 |
| homeostatic | 9dpa | 89.39826688 | 75.26865584 | 82.33346136 | -0.244678637 |
| homeostatic | 9dpa | 46.88320864 | 41.68268823 | 44.28294844 | -0.17445402 |
| homeostatic | 9dpa | 47.97904754 | 8.014396394 | 27.99672197 | -2.576706965 |
| homeostatic | 9dpa | 41.29353655 | 51.70313344 | 46.49833499 | 0.319011218 |
| homeostatic | 9dpa | 95.23189954 | 49.1130582 | 72.17247887 | -0.954032302 |
| homeostatic | 9dpa | 8.346411154 | 49.73313869 | 29.03977492 | 2.576530798 |
| homeostatic | 9dpa | 59.71510916 | 67.80750943 | 63.7613093 | 0.184144357 |
| homeostatic | 9dpa | 142.0765532 | 112.6352322 | 127.3558927 | -0.338125057 |
| homeostatic | 9dpa | 21.18545131 | 39.15397213 | 30.16971172 | 0.888761608 |
| homeostatic | 9dpa | 555.9873803 | 514.6149857 | 535.301183 | -0.114501585 |
| homeostatic | 9dpa | 100.6197672 | 84.12564871 | 92.37270795 | -0.262419072 |
| homeostatic | 9dpa | 89.98112815 | 82.01756378 | 85.99934596 | -0.142051096 |
| homeostatic | 9dpa | 258.7607972 | 279.1535536 | 268.9571754 | 0.114643113 |
| homeostatic | 9dpa | 149.0612904 | 99.36913842 | 124.2152144 | -0.583341572 |
| homeostatic | 9dpa | 43.47835466 | 31.11363164 | 37.29599315 | -0.489443467 |
| homeostatic | 9dpa | 498.9499048 | 410.7613654 | 454.8556351 | -0.283145141 |
| homeostatic | 9dpa | 12.6712615 | 29.3709805 | 21.021121 | 1.211788216 |
| homeostatic | 9dpa | 99.16321562 | 120.3908116 | 109.7770136 | 0.275606975 |
| homeostatic | 9dpa | 37.06729317 | 12.02208954 | 24.54469136 | -1.620852138 |
| homeostatic | 9dpa | 7.783828096 | 23.98192126 | 15.88287468 | 1.628768299 |
| homeostatic | 9dpa | 53.92261174 | 44.78718101 | 49.35489638 | -0.28142164 |
| homeostatic | 9dpa | 92.32973918 | 48.61822724 | 70.47398321 | -0.924171528 |
| homeostatic | 9dpa | 42.94445628 | 7.179563436 | 25.06200986 | -2.574695568 |
| homeostatic | 9dpa | 33.04762859 | 25.22349834 | 29.13556347 | -0.38132123 |
| homeostatic | 9dpa | 99.12162247 | 116.1692882 | 107.6454554 | 0.235263505 |
| homeostatic | 9dpa | 71.06318911 | 37.99469479 | 54.52894195 | -0.898248859 |
| homeostatic | 9dpa | 176.6718883 | 152.8185289 | 164.7452086 | -0.204974571 |
| homeostatic | 9dpa | 42.8954437 | 33.2711682 | 38.08330595 | -0.377106017 |
| homeostatic | 9dpa | 357.1224064 | 406.665289 | 381.8938477 | 0.185761014 |
| homeostatic | 9dpa | 305.8806649 | 335.1748859 | 320.5277754 | 0.135503115 |
| homeostatic | 9dpa | 100.3508458 | 124.8765394 | 112.6136926 | 0.318210862 |
| homeostatic | 9dpa | 53.093232 | 98.43441751 | 75.76382476 | 0.89157698 |

| | | | | | |
|---|---|---|---|---|---|
| homeostatic | 9dpa | 29.08785428 | 21.1574276 | 25.12264094 | -0.446870553 |
| homeostatic | 9dpa | 54.80052971 | 75.7697858 | 65.28515775 | 0.46213626 |
| homeostatic | 9dpa | 23.37694533 | 54.52067407 | 38.9488097 | 1.220610103 |
| homeostatic | 9dpa | 85.95213882 | 96.08894532 | 91.02054207 | 0.17252538 |
| homeostatic | 9dpa | 382.7867198 | 336.0548266 | 359.4207732 | -0.191234367 |
| homeostatic | 9dpa | 67.72871887 | 47.91961903 | 57.82416895 | -0.496144612 |
| homeostatic | 9dpa | 505.1130921 | 544.6925802 | 524.9028362 | 0.107399895 |
| homeostatic | 9dpa | 69.68569405 | 63.5871838 | 66.63643892 | -0.144106831 |
| homeostatic | 9dpa | 350.8185657 | 408.1303332 | 379.4744495 | 0.220424514 |
| homeostatic | 9dpa | 42.02143627 | 101.3298322 | 71.67563423 | 1.270673657 |
| homeostatic | 9dpa | 27.45341449 | 15.66021477 | 21.55681463 | -0.819723688 |
| homeostatic | 9dpa | 38.87557514 | 33.49114233 | 36.18335873 | -0.20664643 |
| homeostatic | 9dpa | 1447.052076 | 1581.633047 | 1514.342562 | 0.128528449 |
| homeostatic | 9dpa | 29.93157565 | 38.4695844 | 34.20058002 | 0.352700111 |
| homeostatic | 9dpa | 2341.402944 | 3043.018543 | 2692.210744 | 0.37804669 |
| homeostatic | 9dpa | 48.60264981 | 34.1422692 | 41.37245951 | -0.501984568 |
| homeostatic | 9dpa | 19894.52476 | 22528.63516 | 21211.57996 | 0.17941052 |
| homeostatic | 9dpa | 107.3706962 | 83.3923963 | 95.38154626 | -0.364566432 |
| homeostatic | 9dpa | 11.35989707 | 26.74884263 | 19.05436985 | 1.232067086 |
| homeostatic | 9dpa | 44.51089943 | 18.55901667 | 31.53495805 | -1.267042999 |
| homeostatic | 9dpa | 237.8437341 | 274.8332491 | 256.3384916 | 0.210463426 |
| homeostatic | 9dpa | 46.1239861 | 11.35372822 | 28.73885716 | -2.016559937 |
| homeostatic | 9dpa | 11566.01743 | 14480.91841 | 13023.46792 | 0.324221152 |
| homeostatic | 9dpa | 141.9353291 | 166.3964438 | 154.1658864 | 0.231489411 |
| homeostatic | 9dpa | 67.05029493 | 48.71659331 | 57.88344412 | -0.457041336 |
| homeostatic | 9dpa | 19.63403459 | 58.55056471 | 39.09229965 | 1.576203129 |
| homeostatic | 9dpa | 85.5221009 | 70.25557729 | 77.88883909 | -0.293649211 |
| homeostatic | 9dpa | 45.98192807 | 35.7894319 | 40.88567998 | -0.349008391 |
| homeostatic | 9dpa | 993.6457932 | 839.3245542 | 916.4851737 | -0.243408104 |
| homeostatic | 9dpa | 165.9991052 | 131.2001101 | 148.5996077 | -0.335468228 |
| homeostatic | 9dpa | 84.71998341 | 68.94084637 | 76.83041489 | -0.295152989 |
| homeostatic | 9dpa | 81.31474511 | 72.91221997 | 77.11348254 | -0.163988726 |
| homeostatic | 9dpa | 208.8358639 | 171.0953877 | 189.9656258 | -0.288938956 |
| homeostatic | 9dpa | 1217.425463 | 1295.467605 | 1256.446534 | 0.090786505 |
| homeostatic | 9dpa | 21.35474318 | 87.88760823 | 54.6211757 | 2.041613515 |
| homeostatic | 9dpa | 22.2992017 | 30.85615385 | 26.57767778 | 0.457499779 |
| homeostatic | 9dpa | 10.65308109 | 43.1075756 | 26.88032835 | 2.016947499 |
| homeostatic | 9dpa | 82.6062263 | 44.74792513 | 63.67707572 | -0.884223796 |
| homeostatic | 9dpa | 98.97661019 | 64.65306825 | 81.81483922 | -0.61158272 |
| homeostatic | 9dpa | 48.89931909 | 8.268450711 | 28.5838849 | -2.563943292 |
| homeostatic | 9dpa | 157.6904833 | 83.17028047 | 120.4303819 | -0.92425642 |
| homeostatic | 9dpa | 36.56850856 | 55.90264513 | 46.23557685 | 0.614829968 |
| homeostatic | 9dpa | 96.35721214 | 112.5963522 | 104.4767822 | 0.222609034 |
| homeostatic | 9dpa | 53.20862381 | 22.67240211 | 37.94051296 | -1.23094021 |
| homeostatic | 9dpa | 120.3204671 | 96.92034039 | 108.6204037 | -0.313257513 |

| | | | | | |
|---|---|---|---|---|---|
| homeostatic | 9dpa | 16.99756071 | 29.90609978 | 23.45183024 | 0.812841545 |
| homeostatic | 9dpa | 16.97103601 | 99.89029089 | 58.43066345 | 2.557972408 |
| homeostatic | 9dpa | 43.95227265 | 33.0512539 | 38.50176328 | -0.396467333 |
| homeostatic | 9dpa | 1193.473579 | 1073.719635 | 1133.596607 | -0.150860287 |
| homeostatic | 9dpa | 56.45465135 | 64.46986217 | 60.46225676 | 0.19581221 |
| homeostatic | 9dpa | 150.8667873 | 166.2372371 | 158.5520122 | 0.139363059 |
| homeostatic | 9dpa | 83.16329614 | 76.05991264 | 79.61160439 | -0.146503756 |
| homeostatic | 9dpa | 800.6600647 | 873.3368088 | 836.9984368 | 0.126958497 |
| homeostatic | 9dpa | 71.07577553 | 143.3477623 | 107.2117689 | 1.012554149 |
| homeostatic | 9dpa | 34.07886957 | 11.16759675 | 22.62323316 | -1.611037419 |
| homeostatic | 9dpa | 122.3057911 | 152.9262466 | 137.6160188 | 0.321081903 |
| homeostatic | 9dpa | 47.41258392 | 53.79306914 | 50.60282653 | 0.169525295 |
| homeostatic | 9dpa | 49.58641973 | 152.7429748 | 101.1646973 | 1.622740664 |
| homeostatic | 9dpa | 1004.277933 | 1129.095221 | 1066.686577 | 0.167871381 |
| homeostatic | 9dpa | 227.5157022 | 244.8172212 | 236.1664617 | 0.108394057 |
| homeostatic | 9dpa | 120.7002113 | 104.3747165 | 112.5374639 | -0.219923994 |
| homeostatic | 9dpa | 430.2055386 | 406.4621821 | 418.3338603 | -0.07862611 |
| homeostatic | 9dpa | 62.52474613 | 75.54985861 | 69.03730237 | 0.269952646 |
| homeostatic | 9dpa | 85.81074739 | 75.58164806 | 80.69619773 | -0.193576155 |
| homeostatic | 9dpa | 165.3266664 | 135.5575842 | 150.4421253 | -0.289626686 |
| homeostatic | 9dpa | 197.533356 | 258.500828 | 228.017092 | 0.387739175 |
| homeostatic | 9dpa | 130.1774673 | 113.1239901 | 121.6507287 | -0.201123316 |
| homeostatic | 9dpa | 46.4115642 | 111.1422547 | 78.77690943 | 1.260757861 |
| homeostatic | 9dpa | 16.1363949 | 65.84806505 | 40.99222998 | 2.029858058 |
| homeostatic | 9dpa | 47.00836834 | 40.7513693 | 43.87986882 | -0.188896493 |
| homeostatic | 9dpa | 98.31966887 | 82.1112126 | 90.21544073 | -0.267500522 |
| homeostatic | 9dpa | 1078.0742 | 1225.98365 | 1152.028925 | 0.185004691 |
| homeostatic | 9dpa | 1059.827311 | 929.8908462 | 994.8590785 | -0.187302804 |
| homeostatic | 9dpa | 62.84282421 | 34.43612483 | 48.63947452 | -0.871033956 |
| homeostatic | 9dpa | 73.02072508 | 12.43664184 | 42.72868346 | -2.554290285 |
| homeostatic | 9dpa | 59.32549308 | 50.6547603 | 54.99012669 | -0.221009022 |
| homeostatic | 9dpa | 53.98170822 | 48.49093776 | 51.23632299 | -0.161536485 |
| homeostatic | 9dpa | 14.31467846 | 26.25087933 | 20.2827789 | 0.868383408 |
| homeostatic | 9dpa | 1283.347037 | 1364.310632 | 1323.828834 | 0.089437303 |
| homeostatic | 9dpa | 134.8412931 | 54.68532981 | 94.76331144 | -1.30267364 |
| homeostatic | 9dpa | 61.3625759 | 42.3941124 | 51.87834415 | -0.525358565 |
| homeostatic | 9dpa | 13.31204769 | 40.12114268 | 26.71659518 | 1.592651925 |
| homeostatic | 9dpa | 40.20998244 | 35.22469834 | 37.71734039 | -0.186420288 |
| homeostatic | 9dpa | 33.81423762 | 38.77941509 | 36.29682635 | 0.203122526 |
| homeostatic | 9dpa | 33.07228509 | 24.97769454 | 29.02498982 | -0.416487472 |
| homeostatic | 9dpa | 35.93651904 | 19.61949029 | 27.77800467 | -0.867394383 |
| homeostatic | 9dpa | 51.21442541 | 34.41176316 | 42.81309429 | -0.574351829 |
| homeostatic | 9dpa | 294.7309703 | 215.9538636 | 255.342417 | -0.449211364 |
| homeostatic | 9dpa | 57.58778485 | 44.20109015 | 50.8944375 | -0.378773499 |
| homeostatic | 9dpa | 79.21559586 | 56.93799638 | 68.07679612 | -0.476525485 |

| | | | | | |
|---|---|---|---|---|---|
| homeostatic | 9dpa | 18.07841757 | 32.8475888 | 25.46300319 | 0.858416391 |
| homeostatic | 9dpa | 63.205484 | 26.68135984 | 44.94342192 | -1.242853342 |
| homeostatic | 9dpa | 284.7335792 | 308.1401655 | 296.4368723 | 0.114185561 |
| homeostatic | 9dpa | 74.25730802 | 103.6848892 | 88.97109861 | 0.479812399 |
| homeostatic | 9dpa | 63.84704615 | 15.05724721 | 39.45214668 | -2.082172716 |
| homeostatic | 9dpa | 26.89647389 | 63.72692722 | 45.31170055 | 1.242633285 |
| homeostatic | 9dpa | 31.71146012 | 36.73007725 | 34.22076869 | 0.202215044 |
| homeostatic | 9dpa | 29.70439455 | 22.19391671 | 25.94915563 | -0.424273952 |
| homeostatic | 9dpa | 112.6353929 | 93.89443629 | 103.2649146 | -0.263884206 |
| homeostatic | 9dpa | 30.63439258 | 58.91819047 | 44.77629152 | 0.941488994 |
| homeostatic | 9dpa | 22.08070228 | 66.99453737 | 44.53761983 | 1.601944702 |
| homeostatic | 9dpa | 364.9485534 | 387.7915887 | 376.370071 | 0.084556573 |
| homeostatic | 9dpa | 30.82628493 | 94.39314978 | 62.60971735 | 1.613948952 |
| homeostatic | 9dpa | 47.31318446 | 59.06168206 | 53.18743326 | 0.309298819 |
| homeostatic | 9dpa | 42.01937097 | 62.50506815 | 52.26221956 | 0.574107559 |
| homeostatic | 9dpa | 46.88657321 | 11.42140577 | 29.15398949 | -2.038346773 |
| homeostatic | 9dpa | 68.00472074 | 86.0933895 | 77.04905512 | 0.340106361 |
| homeostatic | 9dpa | 28.68441741 | 19.47315477 | 24.07878609 | -0.577918133 |
| homeostatic | 9dpa | 222.9899946 | 193.1250345 | 208.0575146 | -0.203667792 |
| homeostatic | 9dpa | 36.47882148 | 24.6295856 | 30.55420354 | -0.57777558 |
| homeostatic | 9dpa | 36.47882148 | 24.6295856 | 30.55420354 | -0.57777558 |
| homeostatic | 9dpa | 36.47882148 | 24.6295856 | 30.55420354 | -0.57777558 |
| homeostatic | 9dpa | 36.47882148 | 24.6295856 | 30.55420354 | -0.57777558 |
| homeostatic | 9dpa | 286.3200639 | 236.0852156 | 261.2026398 | -0.276394901 |
| homeostatic | 9dpa | 27.26684715 | 14.53735724 | 20.90210219 | -0.910119765 |
| homeostatic | 9dpa | 34.79995009 | 50.11963126 | 42.45979068 | 0.519734548 |
| homeostatic | 9dpa | 63.57204616 | 55.31000123 | 59.4410237 | -0.192072639 |
| homeostatic | 9dpa | 136.4480436 | 71.97023707 | 104.2091403 | -0.922359543 |
| homeostatic | 9dpa | 1457.229834 | 1611.586867 | 1534.40835 | 0.145655071 |
| homeostatic | 9dpa | 175.373567 | 144.1325817 | 159.7530744 | -0.28440676 |
| homeostatic | 9dpa | 101.7384955 | 55.31696307 | 78.52772926 | -0.879543575 |
| homeostatic | 9dpa | 21.91733388 | 7.240027772 | 14.57868083 | -1.593289468 |
| homeostatic | 9dpa | 33.12284496 | 17.30900321 | 25.21592408 | -0.9373781 |
| homeostatic | 9dpa | 723.8301811 | 773.4365652 | 748.6333731 | 0.094274392 |
| homeostatic | 9dpa | 100.3236621 | 72.30180227 | 86.3127322 | -0.476420126 |
| homeostatic | 9dpa | 33.38274691 | 7.94555341 | 20.66415016 | -2.077861666 |
| homeostatic | 9dpa | 212.6679701 | 226.8364354 | 219.7522027 | 0.095906625 |
| homeostatic | 9dpa | 106.1755903 | 136.8584814 | 121.5170358 | 0.369404789 |
| homeostatic | 9dpa | 92.76090394 | 107.9494593 | 100.3551816 | 0.223339105 |
| homeostatic | 9dpa | 378.1070109 | 360.0998069 | 369.1034089 | -0.066847792 |
| homeostatic | 9dpa | 401.4938631 | 329.7135403 | 365.6037017 | -0.283389479 |
| homeostatic | 9dpa | 93.12148837 | 30.13280817 | 61.62714827 | -1.629813936 |
| homeostatic | 9dpa | 43.46148169 | 60.69259116 | 52.07703643 | 0.475880166 |
| homeostatic | 9dpa | 232.4096918 | 245.7429611 | 239.0763264 | 0.085758612 |
| homeostatic | 9dpa | 21.6397991 | 13.9770365 | 17.8084178 | -0.640144624 |

| | | | | | |
|---|---|---|---|---|---|
| homeostatic | 9dpa | 45.00874837 | 52.10363306 | 48.55619072 | 0.217537724 |
| homeostatic | 9dpa | 54.37805908 | 13.46576259 | 33.92191083 | -2.013565865 |
| homeostatic | 9dpa | 66.88322322 | 97.05027323 | 81.96674823 | 0.535366412 |
| homeostatic | 9dpa | 12302.50926 | 13323.77549 | 12813.14238 | 0.115096387 |
| homeostatic | 9dpa | 118.0345647 | 105.1665163 | 111.6005405 | -0.167821084 |
| homeostatic | 9dpa | 141.7283592 | 127.5035131 | 134.6159362 | -0.149305244 |
| homeostatic | 9dpa | 9.988432661 | 23.63979528 | 16.81411397 | 1.249317946 |
| homeostatic | 9dpa | 395.5838418 | 427.7389387 | 411.6613903 | 0.108915084 |
| homeostatic | 9dpa | 37.68180399 | 69.48351733 | 53.58266066 | 0.885630266 |
| homeostatic | 9dpa | 366.7218622 | 421.4373941 | 394.0796281 | 0.200946202 |
| homeostatic | 9dpa | 29.53885698 | 16.45488103 | 22.99686901 | -0.841227597 |
| homeostatic | 9dpa | 188.9186152 | 107.3724292 | 148.1455222 | -0.813709149 |
| homeostatic | 9dpa | 106.120391 | 86.76695864 | 96.44367482 | -0.290779969 |
| homeostatic | 9dpa | 269.6128528 | 284.7604965 | 277.1866747 | 0.079809965 |
| homeostatic | 9dpa | 40.67149612 | 22.68445929 | 31.67797771 | -0.834305102 |
| homeostatic | 9dpa | 53.12633105 | 42.90253827 | 48.01443466 | -0.306362408 |
| homeostatic | 9dpa | 21.16408272 | 49.04297181 | 35.10352726 | 1.211824352 |
| homeostatic | 9dpa | 55.32673935 | 79.46934511 | 67.39804223 | 0.524016761 |
| homeostatic | 9dpa | 828.3693946 | 938.1209457 | 883.2451701 | 0.178681986 |
| homeostatic | 9dpa | 1735.107056 | 2326.064468 | 2030.585762 | 0.422653612 |
| homeostatic | 9dpa | 437.3994507 | 413.6309265 | 425.5151886 | -0.082674322 |
| homeostatic | 9dpa | 21.47026604 | 33.05610836 | 27.2631872 | 0.616074604 |
| homeostatic | 9dpa | 405.3329605 | 358.1551842 | 381.7440724 | -0.178707533 |
| homeostatic | 9dpa | 60.16824488 | 122.0171178 | 91.09268134 | 1.018462049 |
| homeostatic | 9dpa | 30.32529386 | 123.1488989 | 76.7370964 | 2.022492371 |
| homeostatic | 9dpa | 112.6886414 | 61.12354068 | 86.90609105 | -0.883387704 |
| homeostatic | 9dpa | 2828.066526 | 3099.025676 | 2963.546101 | 0.131528969 |
| homeostatic | 9dpa | 32.26867148 | 74.91310706 | 53.59088927 | 1.214312 |
| homeostatic | 9dpa | 16.09331261 | 47.77567454 | 31.93449357 | 1.568375611 |
| homeostatic | 9dpa | 92.14314484 | 110.0628925 | 101.1030187 | 0.253649911 |
| homeostatic | 9dpa | 52.15686844 | 71.64075188 | 61.89881016 | 0.461850327 |
| homeostatic | 9dpa | 229.4507621 | 285.7155587 | 257.5831604 | 0.317334701 |
| homeostatic | 9dpa | 246.961251 | 291.3099367 | 269.1355938 | 0.235841952 |
| homeostatic | 9dpa | 581.748277 | 498.6761915 | 540.2122343 | -0.221702739 |
| homeostatic | 9dpa | 38.56660244 | 89.47916117 | 64.02288181 | 1.213597968 |
| homeostatic | 9dpa | 433.5219828 | 500.7886396 | 467.1553112 | 0.207007817 |
| homeostatic | 9dpa | 47.91717859 | 59.33191061 | 53.6245446 | 0.306877639 |
| homeostatic | 9dpa | 20.72283195 | 26.8740738 | 23.79845287 | 0.378369968 |
| homeostatic | 9dpa | 114.0703191 | 142.3972986 | 128.2338088 | 0.314270571 |
| homeostatic | 9dpa | 2337.541171 | 2126.140269 | 2231.84072 | -0.136980541 |
| homeostatic | 9dpa | 32.53525039 | 21.58911095 | 27.06218067 | -0.597135332 |
| homeostatic | 9dpa | 30.81657375 | 17.26292497 | 24.03974936 | -0.821474253 |
| homeostatic | 9dpa | 86.6734111 | 95.47738311 | 91.07539711 | 0.144053268 |
| homeostatic | 9dpa | 14.421385 | 83.78710229 | 49.10424365 | 2.539346296 |
| homeostatic | 9dpa | 23.15750396 | 10.20775203 | 16.68262799 | -1.178131495 |

| | | | | | |
|---|---|---|---|---|---|
| homeostatic | 9dpa | 20.90349379 | 30.8246074 | 25.8640506 | 0.551070186 |
| homeostatic | 9dpa | 85.65429756 | 103.1975541 | 94.42592586 | 0.261022532 |
| homeostatic | 9dpa | 209.4599502 | 275.1617957 | 242.3108729 | 0.391974446 |
| homeostatic | 9dpa | 85.87384203 | 99.95585874 | 92.91485038 | 0.223032594 |
| homeostatic | 9dpa | 91.19178892 | 77.1979074 | 84.19484816 | -0.251733171 |
| homeostatic | 9dpa | 54.77716777 | 43.15334222 | 48.96525499 | -0.327297242 |
| homeostatic | 9dpa | 51.94197737 | 28.53132208 | 40.23664972 | -0.860762722 |
| homeostatic | 9dpa | 78.71577957 | 90.8469702 | 84.78137489 | 0.215583454 |
| homeostatic | 9dpa | 173.1141932 | 244.6967579 | 208.9054755 | 0.499774172 |
| homeostatic | 9dpa | 473.347103 | 400.8757039 | 437.1114035 | -0.238631817 |
| homeostatic | 9dpa | 52.41366345 | 45.08592063 | 48.74979204 | -0.221093473 |
| homeostatic | 9dpa | 100.6744282 | 82.64443948 | 91.65943384 | -0.292380444 |
| homeostatic | 9dpa | 604.2768162 | 503.3559974 | 553.8164068 | -0.265203529 |
| homeostatic | 9dpa | 18.31989439 | 42.75846236 | 30.53917837 | 1.223737515 |
| homeostatic | 9dpa | 66.62693655 | 22.05227097 | 44.33960376 | -1.595655167 |
| homeostatic | 9dpa | 882.7347576 | 757.3758125 | 820.0552851 | -0.221925846 |
| homeostatic | 9dpa | 36.03663221 | 49.33973471 | 42.68818346 | 0.45261259 |
| homeostatic | 9dpa | 135.4568617 | 122.7199433 | 129.0884025 | -0.13938732 |
| homeostatic | 9dpa | 134.4180238 | 109.3640544 | 121.8910391 | -0.301065229 |
| homeostatic | 9dpa | 29789.2545 | 31208.93807 | 30499.09628 | 0.067151551 |
| homeostatic | 9dpa | 22.54692936 | 29.80633531 | 26.17663233 | 0.398732355 |
| homeostatic | 9dpa | 442.5624405 | 482.1018309 | 462.3321357 | 0.122590654 |
| homeostatic | 9dpa | 18.36210454 | 74.09262897 | 46.22736676 | 2.013533405 |
| homeostatic | 9dpa | 98.08824465 | 23.85804761 | 60.97314613 | -2.040017966 |
| homeostatic | 9dpa | 196.0253178 | 108.9975094 | 152.5114136 | -0.845338754 |
| homeostatic | 9dpa | 12.67481864 | 28.14950741 | 20.41216303 | 1.146964847 |
| homeostatic | 9dpa | 97.4744455 | 84.0463308 | 90.76038815 | -0.208610225 |
| homeostatic | 9dpa | 75.51466059 | 24.7697264 | 50.1421935 | -1.605343788 |
| homeostatic | 9dpa | 39.43591397 | 21.77464888 | 30.60528142 | -0.861740841 |
| homeostatic | 9dpa | 30.56452055 | 40.50911488 | 35.53681772 | 0.401759979 |
| homeostatic | 9dpa | 201.4328171 | 152.485253 | 176.959035 | -0.400206357 |
| homeostatic | 9dpa | 901.9227341 | 861.0440049 | 881.4833695 | -0.064873891 |
| homeostatic | 9dpa | 290.2100563 | 274.9966807 | 282.6033685 | -0.074780553 |
| homeostatic | 9dpa | 213.5372889 | 231.9765744 | 222.7569316 | 0.128298961 |
| homeostatic | 9dpa | 93.6140303 | 65.70592012 | 79.65997521 | -0.509434297 |
| homeostatic | 9dpa | 87.14374152 | 72.43524558 | 79.78949355 | -0.257082594 |
| homeostatic | 9dpa | 68.25513374 | 16.49758611 | 42.37635992 | -2.049305904 |
| homeostatic | 9dpa | 25.36235343 | 38.82678722 | 32.09457032 | 0.605238396 |
| homeostatic | 9dpa | 100.1378435 | 32.33579446 | 66.23681896 | -1.630883207 |
| homeostatic | 9dpa | 146.5307963 | 135.2183145 | 140.8745554 | -0.12080853 |
| homeostatic | 9dpa | 340.7721706 | 309.5488899 | 325.1605302 | -0.138673135 |
| homeostatic | 9dpa | 299.0758406 | 355.0600251 | 327.0679328 | 0.249110999 |
| homeostatic | 9dpa | 59.57535022 | 19.60201864 | 39.58868443 | -1.603714907 |
| homeostatic | 9dpa | 54.89415243 | 45.22147363 | 50.05781303 | -0.282894597 |
| homeostatic | 9dpa | 31.24058407 | 55.67460765 | 43.45759586 | 0.835818959 |

| | | | | | |
|---|---|---|---|---|---|
| homeostatic | 9dpa | 31.31419509 | 40.95495391 | 36.1345745 | 0.391858047 |
| homeostatic | 9dpa | 145.1462349 | 134.9895876 | 140.0679112 | -0.106280287 |
| homeostatic | 9dpa | 131.706955 | 110.9341827 | 121.3205688 | -0.251286651 |
| homeostatic | 9dpa | 60.52269573 | 67.15796869 | 63.84033221 | 0.139773541 |
| homeostatic | 9dpa | 32.71342293 | 27.13880355 | 29.92611324 | -0.255997789 |
| homeostatic | 9dpa | 75.67018166 | 61.03435503 | 68.35226835 | -0.314474323 |
| homeostatic | 9dpa | 10.82396039 | 62.73150291 | 36.77773165 | 2.532745366 |
| homeostatic | 9dpa | 24.81699375 | 39.24170854 | 32.02935114 | 0.661678695 |
| homeostatic | 9dpa | 4782.110415 | 4466.827341 | 4624.468878 | -0.098030935 |
| homeostatic | 9dpa | 48.52840297 | 55.76122896 | 52.14481596 | 0.212489162 |
| homeostatic | 9dpa | 179.9137247 | 152.3535547 | 166.1336397 | -0.245465212 |
| homeostatic | 9dpa | 740.1089382 | 647.7769782 | 693.9429582 | -0.190456893 |
| homeostatic | 9dpa | 120.7389856 | 97.37981706 | 109.0594013 | -0.308798522 |
| homeostatic | 9dpa | 219.960758 | 240.6331937 | 230.2969758 | 0.12329794 |
| homeostatic | 9dpa | 18.58026708 | 25.27609567 | 21.92818138 | 0.443055274 |
| homeostatic | 9dpa | 333.1455021 | 274.5114402 | 303.8284711 | -0.276393774 |
| homeostatic | 9dpa | 47.52969529 | 8.181362985 | 27.85552914 | -2.533070537 |
| homeostatic | 9dpa | 192.752819 | 244.1484967 | 218.4506578 | 0.340249919 |
| homeostatic | 9dpa | 192.5626423 | 177.3530743 | 184.9578583 | -0.123698161 |
| homeostatic | 9dpa | 26.50278711 | 81.05964706 | 53.78121709 | 1.612384116 |
| homeostatic | 9dpa | 154.0865277 | 78.19733143 | 116.1419296 | -0.976644586 |
| homeostatic | 9dpa | 757.9398662 | 828.5303378 | 793.235102 | 0.1272959 |
| homeostatic | 9dpa | 592.8676566 | 563.8540195 | 578.3608381 | -0.0754085 |
| homeostatic | 9dpa | 881.6643887 | 669.228283 | 775.4463358 | -0.398492859 |
| homeostatic | 9dpa | 71.72203626 | 49.83030801 | 60.77617213 | -0.523717167 |
| homeostatic | 9dpa | 111.9054732 | 45.26088792 | 78.58318057 | -1.306330107 |
| homeostatic | 9dpa | 1944.716786 | 1725.950531 | 1835.333659 | -0.171952892 |
| homeostatic | 9dpa | 18.45580055 | 44.06250013 | 31.25915034 | 1.252612488 |
| homeostatic | 9dpa | 30.22547545 | 41.44438311 | 35.83492928 | 0.461274163 |
| homeostatic | 9dpa | 47.22252008 | 42.48405975 | 44.85328992 | -0.161843219 |
| homeostatic | 9dpa | 31.50458832 | 36.39497437 | 33.94978134 | 0.204761832 |
| homeostatic | 9dpa | 836.3122113 | 933.8771612 | 885.0946863 | 0.15854401 |
| homeostatic | 9dpa | 725.4048396 | 752.7406035 | 739.0727215 | 0.056671015 |
| homeostatic | 9dpa | 527.3596153 | 499.1742563 | 513.2669358 | -0.078015065 |
| homeostatic | 9dpa | 134.6181809 | 124.7211651 | 129.669673 | -0.109810403 |
| homeostatic | 9dpa | 97.48207584 | 42.00564097 | 69.74385841 | -1.21494872 |
| homeostatic | 9dpa | 2959.156305 | 3234.62995 | 3096.893127 | 0.128105651 |
| homeostatic | 9dpa | 66.46227578 | 79.53429912 | 72.99828745 | 0.253504795 |
| homeostatic | 9dpa | 53.3581281 | 66.83325484 | 60.09569147 | 0.319741105 |
| homeostatic | 9dpa | 91.8876509 | 75.78357592 | 83.83561341 | -0.275234589 |
| homeostatic | 9dpa | 9.470965344 | 54.75171703 | 32.11134119 | 2.528842481 |
| homeostatic | 9dpa | 33.85104652 | 42.6375877 | 38.24431711 | 0.325976666 |
| homeostatic | 9dpa | 13.79646483 | 30.65559808 | 22.22603145 | 1.151592057 |
| homeostatic | 9dpa | 107.9024312 | 130.9119633 | 119.4071973 | 0.277053224 |
| homeostatic | 9dpa | 85.22284076 | 72.69518018 | 78.95901047 | -0.232572864 |

| | | | | | |
|---|---|---|---|---|---|
| homeostatic | 9dpa | 118.567233 | 63.28543264 | 90.9263328 | -0.906698524 |
| homeostatic | 9dpa | 23.83044435 | 56.81632359 | 40.32338397 | 1.254340553 |
| homeostatic | 9dpa | 73.11912591 | 24.4661162 | 48.79262105 | -1.579719341 |
| homeostatic | 9dpa | 37.39547736 | 43.70503507 | 40.55025621 | 0.210406222 |
| homeostatic | 9dpa | 163.9977956 | 113.7291913 | 138.8634934 | -0.525463496 |
| homeostatic | 9dpa | 58.51326884 | 10.1583823 | 34.33582557 | -2.525733343 |
| homeostatic | 9dpa | 247.0753517 | 287.8936123 | 267.484482 | 0.225227523 |
| homeostatic | 9dpa | 78.39422807 | 25.34544607 | 51.86983707 | -1.630856547 |
| homeostatic | 9dpa | 280.1542501 | 309.157131 | 294.6556906 | 0.144462114 |
| homeostatic | 9dpa | 60.30111788 | 69.70877962 | 65.00494875 | 0.213050528 |
| homeostatic | 9dpa | 40.6118921 | 76.94621442 | 58.77905326 | 0.923263992 |
| homeostatic | 9dpa | 40.6118921 | 76.94621442 | 58.77905326 | 0.923263992 |
| homeostatic | 9dpa | 37.59081311 | 25.18973065 | 31.39027188 | -0.569883955 |
| homeostatic | 9dpa | 59.39017373 | 48.88619689 | 54.13818531 | -0.282437739 |
| homeostatic | 9dpa | 144.3854883 | 74.39581324 | 109.3906508 | -0.955030695 |
| homeostatic | 9dpa | 27.82746616 | 12.40175752 | 20.11461184 | -1.158357103 |
| homeostatic | 9dpa | 27.82746616 | 12.40175752 | 20.11461184 | -1.158357103 |
| homeostatic | 9dpa | 27.82746616 | 12.40175752 | 20.11461184 | -1.158357103 |
| homeostatic | 9dpa | 88.39180562 | 61.77131104 | 75.08155833 | -0.516429664 |
| homeostatic | 9dpa | 45.78738569 | 35.36431278 | 40.57584923 | -0.372413716 |
| homeostatic | 9dpa | 26.5045792 | 6.51169707 | 16.50813813 | -2.015396118 |
| homeostatic | 9dpa | 36.5505109 | 16.3191747 | 26.4348428 | -1.164577316 |
| homeostatic | 9dpa | 44.98478651 | 50.66572687 | 47.82525669 | 0.178782769 |
| homeostatic | 9dpa | 114.011613 | 47.73580334 | 80.87370819 | -1.258447912 |
| homeostatic | 9dpa | 22.80354711 | 5.329989359 | 14.06676824 | -2.09916449 |
| homeostatic | 9dpa | 41.46316593 | 13.92396729 | 27.69356661 | -1.567996489 |
| homeostatic | 9dpa | 72.32731993 | 52.26213627 | 62.2947281 | -0.467686583 |
| homeostatic | 9dpa | 19.27812795 | 34.68916319 | 26.98364557 | 0.844589741 |
| homeostatic | 9dpa | 268.5502347 | 307.9506057 | 288.2504202 | 0.195588189 |
| homeostatic | 9dpa | 317.639988 | 165.284118 | 241.462053 | -0.942589595 |
| homeostatic | 9dpa | 8.34346947 | 47.97808262 | 28.16077604 | 2.521964841 |
| homeostatic | 9dpa | 306.3778186 | 269.1741066 | 287.7759626 | -0.189075343 |
| homeostatic | 9dpa | 115.4742618 | 93.38636333 | 104.4303126 | -0.311906399 |
| homeostatic | 9dpa | 19.160453 | 33.23677442 | 26.19861371 | 0.797851071 |
| homeostatic | 9dpa | 43.57688586 | 184.2426221 | 113.909754 | 2.079755092 |
| homeostatic | 9dpa | 36.00081302 | 82.94604579 | 59.47342941 | 1.202937637 |
| homeostatic | 9dpa | 33.73935961 | 27.9451482 | 30.8422539 | -0.271348799 |
| homeostatic | 9dpa | 242.5832276 | 269.9265324 | 256.25488 | 0.147941718 |
| homeostatic | 9dpa | 39.20466632 | 120.3603048 | 79.78248553 | 1.617331299 |
| homeostatic | 9dpa | 87.72348826 | 29.21929304 | 58.47139065 | -1.585141983 |
| homeostatic | 9dpa | 243.7320248 | 162.4122635 | 203.0721441 | -0.586946115 |
| homeostatic | 9dpa | 97.13474836 | 17.00520415 | 57.06997625 | -2.514536277 |
| homeostatic | 9dpa | 43.60664708 | 29.65315632 | 36.6299017 | -0.549357163 |
| homeostatic | 9dpa | 882.322996 | 989.6009229 | 935.9619594 | 0.165183695 |
| homeostatic | 9dpa | 139.6236614 | 185.8531437 | 162.7384026 | 0.411915634 |

| | | | | | |
|---|---|---|---|---|---|
| homeostatic | 9dpa | 49.29550705 | 60.25594814 | 54.7757276 | 0.285860278 |
| homeostatic | 9dpa | 54907.15954 | 61718.14169 | 58312.65062 | 0.168701947 |
| homeostatic | 9dpa | 35.27669008 | 47.2888372 | 41.28276364 | 0.426451243 |
| homeostatic | 9dpa | 26.83440181 | 108.3781458 | 67.6062738 | 2.012521625 |
| homeostatic | 9dpa | 394.569756 | 273.1451082 | 333.8574321 | -0.53226666 |
| homeostatic | 9dpa | 161.2764926 | 208.178011 | 184.7272518 | 0.366521421 |
| homeostatic | 9dpa | 1395.309959 | 1308.377834 | 1351.843896 | -0.091735388 |
| homeostatic | 9dpa | 24.96008943 | 100.4863311 | 62.72321028 | 2.00990808 |
| homeostatic | 9dpa | 5.716287416 | 32.83035254 | 19.27331998 | 2.522479784 |
| homeostatic | 9dpa | 6.495781155 | 37.27712911 | 21.88645513 | 2.520604137 |
| homeostatic | 9dpa | 40.72204284 | 10.15236068 | 25.43720176 | -2.005425799 |
| homeostatic | 9dpa | 106.4801717 | 87.47124087 | 96.97570628 | -0.282741945 |
| homeostatic | 9dpa | 15.20675951 | 45.94665316 | 30.57670633 | 1.593534681 |
| homeostatic | 9dpa | 21.67016587 | 14.44743619 | 18.05880103 | -0.589164698 |
| homeostatic | 9dpa | 75.8729288 | 41.39937966 | 58.63615423 | -0.872175924 |
| homeostatic | 9dpa | 48.81139635 | 59.53110587 | 54.17125111 | 0.291650605 |
| homeostatic | 9dpa | 54.84725079 | 30.15794396 | 42.50259738 | -0.856045298 |
| homeostatic | 9dpa | 40.25471009 | 29.09431335 | 34.67451172 | -0.474344763 |
| homeostatic | 9dpa | 33.54471985 | 17.49588935 | 25.5203046 | -0.945150433 |
| homeostatic | 9dpa | 39.90567522 | 29.6438169 | 34.77474606 | -0.426303301 |
| homeostatic | 9dpa | 123.6479886 | 184.6399828 | 154.1439857 | 0.578821511 |
| homeostatic | 9dpa | 122.710476 | 86.42053133 | 104.5655036 | -0.502043718 |
| homeostatic | 9dpa | 25.34460544 | 29.67256139 | 27.50858341 | 0.239806315 |
| homeostatic | 9dpa | 260.0177254 | 292.7851726 | 276.401449 | 0.1752543 |
| homeostatic | 9dpa | 57.40279635 | 50.25617614 | 53.82948624 | -0.205207273 |
| homeostatic | 9dpa | 326.1298564 | 272.7927625 | 299.4613094 | -0.258239816 |
| homeostatic | 9dpa | 41.93288419 | 7.323484916 | 24.62818456 | -2.516895683 |
| homeostatic | 9dpa | 36.58482678 | 12.38209769 | 24.48346223 | -1.563675798 |
| homeostatic | 9dpa | 2203.916571 | 2018.502314 | 2111.209442 | -0.126503514 |
| homeostatic | 9dpa | 14.43194719 | 59.11825594 | 36.77510157 | 2.031785753 |
| homeostatic | 9dpa | 257.2413579 | 278.2512756 | 267.7463168 | 0.121025228 |
| homeostatic | 9dpa | 41.28597014 | 52.67643862 | 46.98120438 | 0.34286433 |
| homeostatic | 9dpa | 51.46914104 | 35.97276242 | 43.72095173 | -0.514276831 |
| homeostatic | 9dpa | 45.82989809 | 40.0957088 | 42.96280345 | -0.194813106 |
| homeostatic | 9dpa | 79.59021765 | 109.4493063 | 94.51976199 | 0.454935781 |
| homeostatic | 9dpa | 83.29393756 | 45.69975474 | 64.49684615 | -0.865901411 |
| homeostatic | 9dpa | 26.13481215 | 33.30826927 | 29.72154071 | 0.340947398 |
| homeostatic | 9dpa | 73.16986184 | 99.41471331 | 86.29228757 | 0.439573795 |
| homeostatic | 9dpa | 110.2713481 | 135.3607517 | 122.8160499 | 0.29694465 |
| homeostatic | 9dpa | 187.4951297 | 216.9213487 | 202.2082392 | 0.212644831 |
| homeostatic | 9dpa | 237.0087676 | 215.3888459 | 226.1988067 | -0.140780372 |
| homeostatic | 9dpa | 38.69566993 | 9.644742649 | 24.17020629 | -2.00558459 |
| homeostatic | 9dpa | 37.02495939 | 30.14190865 | 33.58343402 | -0.291446855 |
| homeostatic | 9dpa | 23.0386369 | 30.39254597 | 26.71559144 | 0.391324902 |
| homeostatic | 9dpa | 34.53340944 | 6.010797295 | 20.27210337 | -2.515290558 |

| | | | | | |
|---|---|---|---|---|---|
| homeostatic | 9dpa | 1189.84217 | 1110.520255 | 1150.181213 | -0.099770145 |
| homeostatic | 9dpa | 49.59721293 | 40.17691864 | 44.88706579 | -0.312655386 |
| homeostatic | 9dpa | 177.9483904 | 98.89837629 | 138.4233833 | -0.847761837 |
| homeostatic | 9dpa | 27.74318574 | 39.90897347 | 33.8260796 | 0.515005557 |
| homeostatic | 9dpa | 29.05402026 | 68.34059299 | 48.69730663 | 1.234477373 |
| homeostatic | 9dpa | 8.773668706 | 26.35609093 | 17.56487982 | 1.584793044 |
| homeostatic | 9dpa | 686.5016864 | 625.453032 | 655.9773592 | -0.131403736 |
| homeostatic | 9dpa | 519.1593885 | 607.5621284 | 563.3607584 | 0.225740218 |
| homeostatic | 9dpa | 14.81038103 | 84.24194686 | 49.52616394 | 2.507476566 |
| homeostatic | 9dpa | 26.93572546 | 4.675064563 | 15.80539501 | -2.51721601 |
| homeostatic | 9dpa | 40.27995514 | 35.38156533 | 37.83076024 | -0.178433769 |
| homeostatic | 9dpa | 36.3425984 | 28.42806043 | 32.38532941 | -0.349406585 |
| homeostatic | 9dpa | 84.95751813 | 14.97431219 | 49.96591516 | -2.506619392 |
| homeostatic | 9dpa | 34.15623076 | 62.16372543 | 48.15997809 | 0.862256235 |
| homeostatic | 9dpa | 1013.861934 | 964.945661 | 989.4037975 | -0.074614377 |
| homeostatic | 9dpa | 93.6367382 | 30.83613839 | 62.23643829 | -1.602113792 |
| homeostatic | 9dpa | 67.75064881 | 84.13000759 | 75.9403282 | 0.311554279 |
| homeostatic | 9dpa | 41.64702837 | 17.39634964 | 29.521689 | -1.261040991 |
| homeostatic | 9dpa | 11.84896889 | 35.30885441 | 23.57891165 | 1.574089017 |
| homeostatic | 9dpa | 198.7718342 | 144.6555987 | 171.7137165 | -0.462410005 |
| homeostatic | 9dpa | 60.55714054 | 15.22854103 | 37.89284078 | -1.992472988 |
| homeostatic | 9dpa | 31.66171506 | 44.28166966 | 37.97169236 | 0.482646191 |
| homeostatic | 9dpa | 10.29390709 | 40.89420905 | 25.59405807 | 1.991790923 |
| homeostatic | 9dpa | 14.33857969 | 28.70814146 | 21.52336057 | 0.996260273 |
| homeostatic | 9dpa | 732.9250933 | 796.4306066 | 764.67785 | 0.119534944 |
| homeostatic | 9dpa | 219.5693226 | 274.5734179 | 247.0713702 | 0.321898849 |
| homeostatic | 9dpa | 54.06809138 | 93.43330186 | 73.75069662 | 0.790388015 |
| homeostatic | 9dpa | 53.39959086 | 17.73078258 | 35.56518672 | -1.593882163 |
| homeostatic | 9dpa | 85.53566122 | 64.26727075 | 74.90146599 | -0.41454507 |
| homeostatic | 9dpa | 105.0538698 | 151.0038175 | 128.0288436 | 0.524718493 |
| homeostatic | 9dpa | 43.79995668 | 18.5622994 | 31.18112804 | -1.237440151 |
| homeostatic | 9dpa | 1042.310418 | 952.5706064 | 997.4405121 | -0.130110864 |
| homeostatic | 9dpa | 109.1539508 | 145.5123573 | 127.3331541 | 0.412138032 |
| homeostatic | 9dpa | 110.6070445 | 80.84898586 | 95.72801517 | -0.451978726 |
| homeostatic | 9dpa | 125.2092298 | 101.8783084 | 113.5437691 | -0.295427317 |
| homeostatic | 9dpa | 108.5377904 | 99.41816243 | 103.9779764 | -0.120793756 |
| homeostatic | 9dpa | 19.43012025 | 33.60266356 | 26.5163919 | 0.788723302 |
| homeostatic | 9dpa | 15.54008049 | 35.92965885 | 25.73486967 | 1.209769553 |
| homeostatic | 9dpa | 1006.957467 | 959.528479 | 983.2429728 | -0.072029548 |
| homeostatic | 9dpa | 196.0355126 | 175.0656614 | 185.550587 | -0.165807108 |
| homeostatic | 9dpa | 45.04654214 | 61.28044967 | 53.16349591 | 0.436136697 |
| homeostatic | 9dpa | 47.90304396 | 62.39656824 | 55.1498061 | 0.38716407 |
| homeostatic | 9dpa | 509.542744 | 483.1234008 | 496.3330724 | -0.073749581 |
| homeostatic | 9dpa | 108.769562 | 301.1657364 | 204.9676492 | 1.469544755 |
| homeostatic | 9dpa | 583.1345233 | 550.1999833 | 566.6672533 | -0.087358976 |

| | | | | | |
|---|---|---|---|---|---|
| homeostatic | 9dpa | 196.7181045 | 167.697903 | 182.2080037 | -0.227898172 |
| homeostatic | 9dpa | 38615.00035 | 43493.83267 | 41054.41651 | 0.17164351 |
| homeostatic | 9dpa | 28.97191183 | 9.684062309 | 19.32798707 | -1.569699209 |
| homeostatic | 9dpa | 73.86404661 | 37.85255976 | 55.85830319 | -0.967238937 |
| homeostatic | 9dpa | 35.32210366 | 41.7755118 | 38.54880773 | 0.236702029 |
| homeostatic | 9dpa | 1100.854368 | 1217.257301 | 1159.055835 | 0.145868828 |
| homeostatic | 9dpa | 455.4096731 | 425.4411385 | 440.4254058 | -0.093678779 |
| homeostatic | 9dpa | 735.6054186 | 651.8109801 | 693.7081993 | -0.173543093 |
| homeostatic | 9dpa | 25.10377929 | 47.07275801 | 36.08826865 | 0.905769392 |
| homeostatic | 9dpa | 23.17484331 | 29.76977612 | 26.47230972 | 0.368758139 |
| homeostatic | 9dpa | 565.6179807 | 588.3991269 | 577.0085538 | 0.058095681 |
| homeostatic | 9dpa | 48.03809234 | 33.39421913 | 40.71615574 | -0.52946154 |
| homeostatic | 9dpa | 142.3206076 | 164.7966183 | 153.5586129 | 0.209337638 |
| homeostatic | 9dpa | 88.39995334 | 77.744175 | 83.07206417 | -0.177476063 |
| homeostatic | 9dpa | 15.26658631 | 39.25319188 | 27.25988909 | 1.363759936 |
| homeostatic | 9dpa | 33.86914009 | 24.50315986 | 29.18614997 | -0.481391203 |
| homeostatic | 9dpa | 327.3698343 | 415.0998408 | 371.2348375 | 0.343916371 |
| homeostatic | 9dpa | 59.28392835 | 72.6714023 | 65.97766533 | 0.286863687 |
| homeostatic | 9dpa | 52.20237027 | 69.69969314 | 60.95103171 | 0.421038983 |
| homeostatic | 9dpa | 16.17882434 | 48.57846777 | 32.37864606 | 1.58452731 |
| homeostatic | 9dpa | 26.47441336 | 15.40733186 | 20.94087261 | -0.78956254 |
| homeostatic | 9dpa | 74.69300412 | 62.39223125 | 68.54261769 | -0.268613208 |
| homeostatic | 9dpa | 28.13915599 | 33.92777574 | 31.03346587 | 0.245732598 |
| homeostatic | 9dpa | 133.9327854 | 156.0648929 | 144.9988392 | 0.225929674 |
| homeostatic | 9dpa | 10.37296204 | 58.71588115 | 34.5444216 | 2.498690908 |
| homeostatic | 9dpa | 1814.23852 | 1917.359699 | 1865.799109 | 0.080887334 |
| homeostatic | 9dpa | 62.74004318 | 55.40901598 | 59.07452958 | -0.16932955 |
| homeostatic | 9dpa | 39.3745904 | 30.73603103 | 35.05531072 | -0.350041316 |
| homeostatic | 9dpa | 703.3702801 | 664.7627341 | 684.0665071 | -0.083391769 |
| homeostatic | 9dpa | 60.11335577 | 51.21107773 | 55.66221675 | -0.243205107 |
| homeostatic | 9dpa | 78.4114233 | 62.31804492 | 70.36473411 | -0.328611369 |
| homeostatic | 9dpa | 78.4114233 | 62.31804492 | 70.36473411 | -0.328611369 |
| homeostatic | 9dpa | 78.4114233 | 62.31804492 | 70.36473411 | -0.328611369 |
| homeostatic | 9dpa | 78.4114233 | 62.31804492 | 70.36473411 | -0.328611369 |
| homeostatic | 9dpa | 51.760109 | 41.90312607 | 46.83161753 | -0.317938474 |
| homeostatic | 9dpa | 160.5952189 | 185.3439175 | 172.9695682 | 0.204686075 |
| homeostatic | 9dpa | 797.512526 | 755.4960996 | 776.5043128 | -0.079867204 |
| homeostatic | 9dpa | 114.6961926 | 139.8149369 | 127.2555648 | 0.283842829 |
| homeostatic | 9dpa | 824.914089 | 957.8099569 | 891.3620229 | 0.215399487 |
| homeostatic | 9dpa | 61.41025561 | 35.87545602 | 48.64285581 | -0.780153502 |
| homeostatic | 9dpa | 37.93309796 | 73.58745745 | 55.76027771 | 0.953038201 |
| homeostatic | 9dpa | 384.7679035 | 355.0462874 | 369.9070954 | -0.116641193 |
| homeostatic | 9dpa | 81.97428222 | 26.9078586 | 54.44107041 | -1.608150338 |
| homeostatic | 9dpa | 88.15232548 | 107.7036833 | 97.92800441 | 0.289952935 |
| homeostatic | 9dpa | 250.2135799 | 188.740308 | 219.4769439 | -0.407337556 |

| | | | | | |
|---|---|---|---|---|---|
| homeostatic | 9dpa | 44.67639271 | 54.97515635 | 49.82577453 | 0.303789269 |
| homeostatic | 9dpa | 824.4064071 | 919.1614265 | 871.7839168 | 0.156325482 |
| homeostatic | 9dpa | 175.4759788 | 211.0454919 | 193.2607354 | 0.263595469 |
| homeostatic | 9dpa | 8243.120182 | 7814.549882 | 8028.835032 | -0.076921813 |
| homeostatic | 9dpa | 52.32168464 | 33.42097601 | 42.87133033 | -0.634521172 |
| homeostatic | 9dpa | 4.676962432 | 26.52329093 | 15.60012668 | 2.503457215 |
| homeostatic | 9dpa | 16.64005962 | 93.56180299 | 55.1009313 | 2.49164848 |
| homeostatic | 9dpa | 118.97815 | 92.1740025 | 105.5760762 | -0.37262806 |
| homeostatic | 9dpa | 204.7939058 | 183.8178766 | 194.3058912 | -0.147981774 |
| homeostatic | 9dpa | 20.52042491 | 59.90616692 | 40.21329592 | 1.542509525 |
| homeostatic | 9dpa | 47.76422002 | 34.85684979 | 41.3105349 | -0.458318747 |
| homeostatic | 9dpa | 388.6197645 | 466.9943072 | 427.8070358 | 0.26443479 |
| homeostatic | 9dpa | 14.29071854 | 55.42931038 | 34.86001446 | 1.955964988 |
| homeostatic | 9dpa | 43.89816073 | 34.54194399 | 39.22005236 | -0.352321584 |
| homeostatic | 9dpa | 342.1304901 | 160.2256372 | 251.1780636 | -1.094242637 |
| homeostatic | 9dpa | 881.6592635 | 914.3516724 | 898.0054679 | 0.049422209 |
| homeostatic | 9dpa | 539.4000968 | 250.5602388 | 394.9801678 | -1.106013053 |
| homeostatic | 9dpa | 121.1602105 | 97.48543433 | 109.3228224 | -0.311563477 |
| homeostatic | 9dpa | 57.08520302 | 43.05493431 | 50.07006867 | -0.403522522 |
| homeostatic | 9dpa | 63.78607621 | 55.04247392 | 59.41427507 | -0.219830527 |
| homeostatic | 9dpa | 68.70999896 | 30.20178819 | 49.45589357 | -1.182135927 |
| homeostatic | 9dpa | 57.75151938 | 65.35416588 | 61.55284263 | 0.189981553 |
| homeostatic | 9dpa | 9.921963694 | 55.93086845 | 32.92641607 | 2.492639624 |
| homeostatic | 9dpa | 24.95941204 | 12.06409232 | 18.51175218 | -1.039018962 |
| homeostatic | 9dpa | 166.0200527 | 177.4804309 | 171.7502418 | 0.090578259 |
| homeostatic | 9dpa | 1272.228781 | 1435.551162 | 1353.889972 | 0.174954657 |
| homeostatic | 9dpa | 166.575651 | 116.3724946 | 141.4740728 | -0.515253313 |
| homeostatic | 9dpa | 56.1408152 | 39.04435872 | 47.59258696 | -0.524610851 |
| homeostatic | 9dpa | 72.50235992 | 31.96547414 | 52.23391703 | -1.182384076 |
| homeostatic | 9dpa | 22.11356013 | 32.0949611 | 27.10426061 | 0.531967919 |
| homeostatic | 9dpa | 102.4726026 | 42.76843199 | 72.62051732 | -1.261792477 |
| homeostatic | 9dpa | 205.9713936 | 225.1013576 | 215.5363756 | 0.122016184 |
| homeostatic | 9dpa | 226.7913559 | 181.8040281 | 204.297692 | -0.320172176 |
| homeostatic | 9dpa | 49.9011741 | 8.849229351 | 29.37520172 | -2.49062187 |
| homeostatic | 9dpa | 1107.858791 | 1050.550797 | 1079.204794 | -0.076061546 |
| homeostatic | 9dpa | 101.8285307 | 149.564308 | 125.6964194 | 0.553576527 |
| homeostatic | 9dpa | 50.90318506 | 26.87103266 | 38.88710886 | -0.921158176 |
| homeostatic | 9dpa | 47.24607573 | 55.80970612 | 51.52789092 | 0.245446689 |
| homeostatic | 9dpa | 120.3237585 | 64.27157096 | 92.29766474 | -0.905790944 |
| homeostatic | 9dpa | 192.6534747 | 179.6537581 | 186.1536164 | -0.107233921 |
| homeostatic | 9dpa | 131.3789925 | 162.9637608 | 147.1713767 | 0.313224789 |
| homeostatic | 9dpa | 673.4052321 | 605.3295313 | 639.3673817 | -0.1541336 |
| homeostatic | 9dpa | 266.089229 | 238.5718747 | 252.3305519 | -0.159883089 |
| homeostatic | 9dpa | 592.870892 | 617.6408604 | 605.2558762 | 0.056269813 |
| homeostatic | 9dpa | 80.48464518 | 109.7327027 | 95.10867396 | 0.442681182 |

| | | | | | |
|---|---|---|---|---|---|
| homeostatic | 9dpa | 28.01996525 | 34.52555911 | 31.27276218 | 0.306131322 |
| homeostatic | 9dpa | 118.8274306 | 106.691596 | 112.7595133 | -0.163826976 |
| homeostatic | 9dpa | 98.9015906 | 109.652071 | 104.2768308 | 0.144174966 |
| homeostatic | 9dpa | 45.16957407 | 54.58063692 | 49.8751055 | 0.271860449 |
| homeostatic | 9dpa | 114.5217765 | 80.83495602 | 97.67836624 | -0.504145175 |
| homeostatic | 9dpa | 66.39898334 | 57.33260636 | 61.86579485 | -0.206787986 |
| homeostatic | 9dpa | 237.136982 | 306.5319009 | 271.8344415 | 0.368348164 |
| homeostatic | 9dpa | 38.21527455 | 32.89496163 | 35.55511809 | -0.235103352 |
| homeostatic | 9dpa | 525.6273164 | 490.8547851 | 508.2410508 | -0.095361376 |
| homeostatic | 9dpa | 21.35976841 | 29.34613153 | 25.35294997 | 0.449749875 |
| homeostatic | 9dpa | 30.12166003 | 39.58823151 | 34.85494577 | 0.398823164 |
| homeostatic | 9dpa | 55.6303785 | 33.51001015 | 44.57019432 | -0.728078547 |
| homeostatic | 9dpa | 355.7318421 | 332.0109297 | 343.8713859 | -0.097564677 |
| homeostatic | 9dpa | 56.10922324 | 24.52492407 | 40.31707366 | -1.190260772 |
| homeostatic | 9dpa | 23.16267908 | 43.31604451 | 33.23936179 | 0.903750449 |
| homeostatic | 9dpa | 46.96185779 | 31.74404129 | 39.35294954 | -0.556615749 |
| homeostatic | 9dpa | 68.99545345 | 61.78872757 | 65.39209051 | -0.167778517 |
| homeostatic | 9dpa | 65.86490851 | 57.8808136 | 61.87286106 | -0.185416444 |
| homeostatic | 9dpa | 561.8939913 | 522.0680682 | 541.9810298 | -0.103636359 |
| homeostatic | 9dpa | 71.71784577 | 54.69891884 | 63.2083823 | -0.384544866 |
| homeostatic | 9dpa | 98.10621224 | 106.3625632 | 102.2343877 | 0.114607344 |
| homeostatic | 9dpa | 88.56166873 | 52.61143214 | 70.58655043 | -0.748137598 |
| homeostatic | 9dpa | 173.6435644 | 240.2613014 | 206.9524329 | 0.468306116 |
| homeostatic | 9dpa | 163.9248044 | 152.2919782 | 158.1083913 | -0.098474127 |
| homeostatic | 9dpa | 46.56038343 | 21.02718653 | 33.79378498 | -1.140938926 |
| homeostatic | 9dpa | 233.394835 | 176.249183 | 204.822009 | -0.405541816 |
| homeostatic | 9dpa | 23.86029505 | 32.65561014 | 28.2579526 | 0.459086529 |
| homeostatic | 9dpa | 241.7543329 | 205.6623412 | 223.708337 | -0.22817405 |
| homeostatic | 9dpa | 1112.625134 | 1016.830085 | 1064.72761 | -0.128287265 |
| homeostatic | 9dpa | 78.79218738 | 59.50664788 | 69.14941763 | -0.403570866 |
| homeostatic | 9dpa | 135.2660082 | 160.9129518 | 148.08948 | 0.25297614 |
| homeostatic | 9dpa | 77.74147711 | 90.50289499 | 84.12218605 | 0.215650964 |
| homeostatic | 9dpa | 53.97418297 | 27.9623621 | 40.96827254 | -0.950275264 |
| homeostatic | 9dpa | 101.6627749 | 122.4754102 | 112.0690926 | 0.272543868 |
| homeostatic | 9dpa | 17.78915715 | 26.95514754 | 22.37215235 | 0.605302633 |
| homeostatic | 9dpa | 33.59355268 | 8.515296168 | 21.05442442 | -1.972453849 |
| homeostatic | 9dpa | 127.0967526 | 169.6224545 | 148.3596035 | 0.417622466 |
| homeostatic | 9dpa | 4489.44768 | 4312.262668 | 4400.855174 | -0.057690672 |
| homeostatic | 9dpa | 419.5697126 | 380.3240695 | 399.9468911 | -0.140330207 |
| homeostatic | 9dpa | 91.26071941 | 79.22194517 | 85.24133229 | -0.205334061 |
| homeostatic | 9dpa | 19.80239892 | 44.45708081 | 32.12973986 | 1.167556774 |
| homeostatic | 9dpa | 69.68465713 | 49.52448969 | 59.60457341 | -0.490236531 |
| homeostatic | 9dpa | 55.66710573 | 64.21232767 | 59.9397167 | 0.209256608 |
| homeostatic | 9dpa | 143.7598848 | 113.3619289 | 128.5609069 | -0.343569633 |
| homeostatic | 9dpa | 82.8995348 | 111.8662098 | 97.3828723 | 0.434911475 |

| | | | | | |
|---|---|---|---|---|---|
| homeostatic | 9dpa | 35.07627417 | 46.87765678 | 40.97696548 | 0.424035317 |
| homeostatic | 9dpa | 176.9948886 | 205.8790955 | 191.436992 | 0.219749057 |
| homeostatic | 9dpa | 25.45451258 | 37.6055069 | 31.53000974 | 0.559480767 |
| homeostatic | 9dpa | 85.55837406 | 66.63370197 | 76.09603801 | -0.36695607 |
| homeostatic | 9dpa | 147.2372334 | 119.1262645 | 133.1817489 | -0.309463803 |
| homeostatic | 9dpa | 121.3130334 | 30.23890546 | 75.77596944 | -2.004266961 |
| homeostatic | 9dpa | 166.1071728 | 186.6122573 | 176.3597151 | 0.169816617 |
| homeostatic | 9dpa | 31.12049535 | 26.02333437 | 28.57191486 | -0.280454292 |
| homeostatic | 9dpa | 57.79734595 | 47.69771037 | 52.74752816 | -0.283413226 |
| homeostatic | 9dpa | 25.03040841 | 98.98708374 | 62.00874608 | 1.982631502 |
| homeostatic | 9dpa | 820.2584721 | 873.0733072 | 846.6658896 | 0.091133987 |
| homeostatic | 9dpa | 51.12203772 | 84.73259422 | 67.92731597 | 0.730193151 |
| homeostatic | 9dpa | 205.2622363 | 191.5856956 | 198.4239659 | -0.095741248 |
| homeostatic | 9dpa | 65.60645606 | 88.66173946 | 77.13409776 | 0.435679104 |
| homeostatic | 9dpa | 107.1122091 | 19.2894853 | 63.2008472 | -2.473641798 |
| homeostatic | 9dpa | 123.477461 | 176.8513318 | 150.1643964 | 0.518157455 |
| homeostatic | 9dpa | 266.0910486 | 234.8086446 | 250.4498466 | -0.17798675 |
| homeostatic | 9dpa | 259.9481945 | 282.1347813 | 271.0414879 | 0.112936795 |
| homeostatic | 9dpa | 28.57863841 | 62.66822195 | 45.62343018 | 1.131121016 |
| homeostatic | 9dpa | 229.3765683 | 201.8414612 | 215.6090148 | -0.180835151 |
| homeostatic | 9dpa | 30.76881528 | 21.10132403 | 25.93506965 | -0.547524 |
| homeostatic | 9dpa | 30.89305703 | 10.15952893 | 20.52629298 | -1.605341424 |
| homeostatic | 9dpa | 299.8933642 | 132.9470626 | 216.4202134 | -1.173907338 |
| homeostatic | 9dpa | 33.67954747 | 43.27392251 | 38.47673499 | 0.350554984 |
| homeostatic | 9dpa | 446.5245503 | 617.5320194 | 532.0282848 | 0.468686 |
| homeostatic | 9dpa | 1417.096892 | 1515.821597 | 1466.459244 | 0.09653624 |
| homeostatic | 9dpa | 123.0552148 | 177.2932261 | 150.1742205 | 0.526115128 |
| homeostatic | 9dpa | 229.7556018 | 116.967465 | 173.3615334 | -0.975342546 |
| homeostatic | 9dpa | 40.03145514 | 18.52268765 | 29.27707139 | -1.105763424 |
| homeostatic | 9dpa | 168.8333118 | 159.3616913 | 164.0975015 | -0.083417019 |
| homeostatic | 9dpa | 91.4507292 | 79.99266368 | 85.72169644 | -0.183356023 |
| homeostatic | 9dpa | 63.8110568 | 21.43989621 | 42.62547651 | -1.573168036 |
| homeostatic | 9dpa | 622.5292232 | 537.3583241 | 579.9437737 | -0.214213768 |
| homeostatic | 9dpa | 113.051157 | 77.19428789 | 95.12272247 | -0.549477617 |
| homeostatic | 9dpa | 81.39842367 | 72.09653236 | 76.74747802 | -0.172465062 |
| homeostatic | 9dpa | 11.04945957 | 61.48001847 | 36.26473902 | 2.474380627 |
| homeostatic | 9dpa | 33.95313798 | 26.94995147 | 30.45154473 | -0.324199716 |
| homeostatic | 9dpa | 48.22594092 | 28.82726556 | 38.52660324 | -0.741591226 |
| homeostatic | 9dpa | 127.9440731 | 41.8669545 | 84.90551381 | -1.61367134 |
| homeostatic | 9dpa | 47.80388941 | 71.13113223 | 59.46751082 | 0.580122599 |
| homeostatic | 9dpa | 5001.762933 | 4692.312621 | 4847.037777 | -0.092336287 |
| homeostatic | 9dpa | 59.7470489 | 86.17513293 | 72.96109091 | 0.53209059 |
| homeostatic | 9dpa | 27.99671993 | 154.958855 | 91.47778744 | 2.468705931 |
| homeostatic | 9dpa | 23.52396538 | 8.133435666 | 15.82870053 | -1.526595511 |
| homeostatic | 9dpa | 151.0151222 | 164.3010042 | 157.6580632 | 0.117538314 |

| | | | | | |
|---|---|---|---|---|---|
| homeostatic | 9dpa | 38.08211879 | 55.82689372 | 46.95450625 | 0.55666353 |
| homeostatic | 9dpa | 22.81595972 | 38.51951955 | 30.66773964 | 0.751083063 |
| homeostatic | 9dpa | 254.9651983 | 274.8810615 | 264.9231299 | 0.10447957 |
| homeostatic | 9dpa | 114.6209077 | 70.66308402 | 92.64199585 | -0.69965939 |
| homeostatic | 9dpa | 19.15806702 | 55.09090824 | 37.12448763 | 1.522361425 |
| homeostatic | 9dpa | 13.07895214 | 50.36297841 | 31.72096528 | 1.942816395 |
| homeostatic | 9dpa | 45.93765538 | 37.70321422 | 41.8204348 | -0.281439116 |
| homeostatic | 9dpa | 53.63130368 | 73.6456309 | 63.63846729 | 0.458016387 |
| homeostatic | 9dpa | 910.2115999 | 807.6146305 | 858.9131152 | -0.17312037 |
| homeostatic | 9dpa | 13.34093123 | 25.52307099 | 19.43200111 | 0.937375654 |
| homeostatic | 9dpa | 127.2626534 | 106.2679936 | 116.7653235 | -0.262946083 |
| homeostatic | 9dpa | 62.45555061 | 73.38071909 | 67.91813485 | 0.227337436 |
| homeostatic | 9dpa | 218.2976003 | 195.0234513 | 206.6605258 | -0.164409811 |
| homeostatic | 9dpa | 34.30229266 | 63.93599521 | 49.11914393 | 0.894087808 |
| homeostatic | 9dpa | 1799.646472 | 1638.479015 | 1719.062744 | -0.135126021 |
| homeostatic | 9dpa | 37.17807927 | 47.96538636 | 42.57173282 | 0.353745633 |
| homeostatic | 9dpa | 41.33873541 | 23.69637215 | 32.51755378 | -0.80560556 |
| homeostatic | 9dpa | 214.5849336 | 200.6752509 | 207.6300923 | -0.086565398 |
| homeostatic | 9dpa | 108.3156288 | 115.953371 | 112.1344999 | 0.107559497 |
| homeostatic | 9dpa | 70.47383933 | 84.31110938 | 77.39247436 | 0.255651496 |
| homeostatic | 9dpa | 463.6160583 | 397.5330573 | 430.5745578 | -0.224767181 |
| homeostatic | 9dpa | 387.3649755 | 359.6935857 | 373.5292806 | -0.109229392 |
| homeostatic | 9dpa | 406.6099925 | 371.8707062 | 389.2403493 | -0.124498669 |
| homeostatic | 9dpa | 70.62378834 | 40.99583449 | 55.80981141 | -0.783036342 |
| homeostatic | 9dpa | 1037.449172 | 1095.040147 | 1066.24466 | 0.076013218 |
| homeostatic | 9dpa | 81.42710852 | 97.27970633 | 89.35340742 | 0.257854349 |
| homeostatic | 9dpa | 92.92506377 | 79.29212347 | 86.10859362 | -0.222752334 |
| homeostatic | 9dpa | 49.43846548 | 63.81344008 | 56.62595278 | 0.372146368 |
| homeostatic | 9dpa | 35.64567932 | 56.2276337 | 45.93665651 | 0.658236536 |
| homeostatic | 9dpa | 28.1384819 | 23.29857194 | 25.71852692 | -0.287397298 |
| homeostatic | 9dpa | 16.12815787 | 27.71589773 | 21.9220278 | 0.783808598 |
| homeostatic | 9dpa | 5004.590112 | 4256.058428 | 4630.32427 | -0.233657219 |
| homeostatic | 9dpa | 126.4424818 | 185.9744266 | 156.2084542 | 0.555866475 |
| homeostatic | 9dpa | 130.1451632 | 119.9576183 | 125.0513908 | -0.111252965 |
| homeostatic | 9dpa | 87.31758699 | 97.68432465 | 92.50095582 | 0.152608769 |
| homeostatic | 9dpa | 32.57552212 | 57.41489762 | 44.99520987 | 0.817744303 |
| homeostatic | 9dpa | 98.25664983 | 33.07196575 | 65.66430779 | -1.570144065 |
| homeostatic | 9dpa | 170.8861006 | 121.9201131 | 146.4031068 | -0.487419185 |
| homeostatic | 9dpa | 443.5121901 | 373.5332774 | 408.5227337 | -0.246620835 |
| homeostatic | 9dpa | 13.5112248 | 74.62727612 | 44.06925046 | 2.465680448 |
| homeostatic | 9dpa | 49.38354006 | 66.17844902 | 57.78099454 | 0.414308462 |
| homeostatic | 9dpa | 39.97630535 | 33.65625883 | 36.81628209 | -0.239591299 |
| homeostatic | 9dpa | 18.48573961 | 55.14727631 | 36.81650796 | 1.577225325 |
| homeostatic | 9dpa | 370.4923709 | 221.552043 | 296.0222069 | -0.742362857 |
| homeostatic | 9dpa | 5.862978547 | 32.60697117 | 19.23497486 | 2.471792093 |

| | | | | | |
|---|---|---|---|---|---|
| homeostatic | 9dpa | 401.470153 | 379.5843512 | 390.5272521 | -0.082355983 |
| homeostatic | 9dpa | 88.95844386 | 38.99034828 | 63.97439607 | -1.189904887 |
| homeostatic | 9dpa | 314.9581014 | 334.1100324 | 324.5340669 | 0.082854786 |
| homeostatic | 9dpa | 7017.106516 | 6102.41632 | 6559.761418 | -0.201675389 |
| homeostatic | 9dpa | 118.9501248 | 164.7797915 | 141.8649581 | 0.468818564 |
| homeostatic | 9dpa | 38.58854904 | 29.77911089 | 34.18382997 | -0.392783951 |
| homeostatic | 9dpa | 89.03441298 | 101.9625274 | 95.49847019 | 0.190699464 |
| homeostatic | 9dpa | 89.11686899 | 110.3935858 | 99.75522738 | 0.306819017 |
| homeostatic | 9dpa | 128.6839866 | 72.74894083 | 100.7164637 | -0.822499786 |
| homeostatic | 9dpa | 80.03482493 | 100.4903695 | 90.26259719 | 0.329478747 |
| homeostatic | 9dpa | 15.93780715 | 46.88690965 | 31.4123584 | 1.554508142 |
| homeostatic | 9dpa | 28.89037022 | 21.31796748 | 25.10416885 | -0.449531997 |
| homeostatic | 9dpa | 341.5806075 | 460.9225557 | 401.2515816 | 0.433216369 |
| homeostatic | 9dpa | 345.0010516 | 328.6388924 | 336.819972 | -0.073271774 |
| homeostatic | 9dpa | 89.47071299 | 133.7552118 | 111.6129624 | 0.58094006 |
| homeostatic | 9dpa | 130.1213828 | 120.4022598 | 125.2618213 | -0.104407611 |
| homeostatic | 9dpa | 19.63189812 | 26.7707786 | 23.20133836 | 0.439263315 |
| homeostatic | 9dpa | 763.1713473 | 702.2740436 | 732.7226955 | -0.122141406 |
| homeostatic | 9dpa | 118.6528661 | 126.1843295 | 122.4185978 | 0.097276456 |
| homeostatic | 9dpa | 44.39294607 | 8.014396394 | 26.20367123 | -2.464272987 |
| homeostatic | 9dpa | 49.89546565 | 55.49156144 | 52.69351354 | 0.156805847 |
| homeostatic | 9dpa | 97.3105822 | 88.84904316 | 93.07981268 | -0.133461984 |
| homeostatic | 9dpa | 87.43309166 | 151.8456323 | 119.639362 | 0.796885342 |
| homeostatic | 9dpa | 20.67637857 | 33.58145052 | 27.12891454 | 0.704587132 |
| homeostatic | 9dpa | 30.02796602 | 34.94580937 | 32.48688769 | 0.219106583 |
| homeostatic | 9dpa | 32.48623329 | 18.44718948 | 25.46671139 | -0.81324743 |
| homeostatic | 9dpa | 30.99124714 | 39.14600299 | 35.06862506 | 0.335789926 |
| homeostatic | 9dpa | 67.72220888 | 87.69985697 | 77.71103292 | 0.374135152 |
| homeostatic | 9dpa | 2832.718209 | 2976.762607 | 2904.740408 | 0.072514347 |
| homeostatic | 9dpa | 89.32754332 | 63.46051699 | 76.39403016 | -0.493023333 |
| homeostatic | 9dpa | 162.9077351 | 66.6135835 | 114.7606593 | -1.288160364 |
| homeostatic | 9dpa | 78.6682822 | 63.42711085 | 71.04769652 | -0.301398825 |
| homeostatic | 9dpa | 18.77105139 | 74.33434841 | 46.5526999 | 1.984619225 |
| homeostatic | 9dpa | 29.07463075 | 20.3264125 | 24.70052163 | -0.511357176 |
| homeostatic | 9dpa | 142.7210347 | 114.9777332 | 128.8493839 | -0.312697072 |
| homeostatic | 9dpa | 105.3838364 | 94.61600826 | 99.99992232 | -0.159734784 |
| homeostatic | 9dpa | 112.4712773 | 28.11273242 | 70.29200485 | -2.000132965 |
| homeostatic | 9dpa | 4.960981847 | 27.48582429 | 16.22340307 | 2.465931594 |
| homeostatic | 9dpa | 15.73228829 | 25.8814538 | 20.80687105 | 0.722098398 |
| homeostatic | 9dpa | 108.1344807 | 36.47014171 | 72.30231122 | -1.569325236 |
| homeostatic | 9dpa | 68.57725519 | 52.07183202 | 60.32454361 | -0.408480864 |
| homeostatic | 9dpa | 204.7576696 | 167.5107201 | 186.1341949 | -0.290414846 |
| homeostatic | 9dpa | 89.9849674 | 96.76680379 | 93.3758856 | 0.111590419 |
| homeostatic | 9dpa | 109.3237262 | 88.14188248 | 98.73280436 | -0.305611244 |
| homeostatic | 9dpa | 109.3237262 | 88.14188248 | 98.73280436 | -0.305611244 |

| | | | | | |
|---|---|---|---|---|---|
| homeostatic | 9dpa | 452.2401154 | 401.8250476 | 427.0325815 | -0.171196649 |
| homeostatic | 9dpa | 52.76010865 | 41.02526167 | 46.89268516 | -0.362165668 |
| homeostatic | 9dpa | 57.26360711 | 47.14314642 | 52.20337677 | -0.283004981 |
| homeostatic | 9dpa | 30.64064408 | 22.46112689 | 26.55088548 | -0.437304103 |
| homeostatic | 9dpa | 48.63843662 | 59.20451686 | 53.92147674 | 0.287199953 |
| homeostatic | 9dpa | 183.1925177 | 199.0591085 | 191.1258131 | 0.122365889 |
| homeostatic | 9dpa | 131.6299831 | 148.694676 | 140.1623295 | 0.173331851 |
| homeostatic | 9dpa | 55.31498342 | 24.52516938 | 39.9200764 | -1.172087087 |
| homeostatic | 9dpa | 18.54795969 | 26.50275635 | 22.52535802 | 0.507531654 |
| homeostatic | 9dpa | 432.3367525 | 386.4716891 | 409.4042208 | -0.162162375 |
| homeostatic | 9dpa | 75.74308192 | 45.93382997 | 60.83845594 | -0.72680234 |
| homeostatic | 9dpa | 111.205707 | 124.3953141 | 117.8005105 | 0.167469252 |
| homeostatic | 9dpa | 260.481757 | 221.3305641 | 240.9061606 | -0.239643653 |
| homeostatic | 9dpa | 116.1233511 | 21.20475712 | 68.66405409 | -2.451288079 |
| homeostatic | 9dpa | 65.54055945 | 126.53634 | 96.03844973 | 0.948474791 |
| homeostatic | 9dpa | 567.6351326 | 611.7218329 | 589.6784827 | 0.10594466 |
| homeostatic | 9dpa | 52.64801705 | 45.35012291 | 48.99906998 | -0.233862927 |
| homeostatic | 9dpa | 6.716370662 | 27.59909277 | 17.15773171 | 2.039858831 |
| homeostatic | 9dpa | 32.52173315 | 45.78335434 | 39.15254374 | 0.492682503 |
| homeostatic | 9dpa | 19.0530251 | 27.43788479 | 23.24545494 | 0.520619953 |
| homeostatic | 9dpa | 99.43688921 | 25.11266627 | 62.27477774 | -1.984322708 |
| homeostatic | 9dpa | 76.36069856 | 13.95949594 | 45.16009725 | -2.452162653 |
| homeostatic | 9dpa | 31.7301247 | 25.90714061 | 28.81863266 | -0.29159534 |
| homeostatic | 9dpa | 213.6665102 | 56.27571916 | 134.9711147 | -1.924809067 |
| homeostatic | 9dpa | 3189.574426 | 3895.419082 | 3542.496754 | 0.288313048 |
| homeostatic | 9dpa | 2310.515908 | 746.0044287 | 1528.260168 | -1.630918631 |
| homeostatic | 9dpa | 6.495781155 | 26.54533426 | 16.52055771 | 2.030378225 |
| homeostatic | 9dpa | 163.0876032 | 191.6840096 | 177.3858064 | 0.234521725 |
| homeostatic | 9dpa | 31.06745232 | 76.53366009 | 53.8005562 | 1.300598802 |
| homeostatic | 9dpa | 70.7225584 | 93.02673198 | 81.87464519 | 0.400351196 |
| homeostatic | 9dpa | 27.6746457 | 51.28836403 | 39.48150487 | 0.884782049 |
| homeostatic | 9dpa | 63.33978354 | 83.64984937 | 73.49481646 | 0.402460143 |
| homeostatic | 9dpa | 41.91196403 | 34.41044226 | 38.16120315 | -0.284302946 |
| homeostatic | 9dpa | 143.2890772 | 153.9844568 | 148.636767 | 0.093264005 |
| homeostatic | 9dpa | 29.31122898 | 51.23895706 | 40.27509302 | 0.805368557 |
| homeostatic | 9dpa | 315.9890885 | 355.7424256 | 335.865757 | 0.173771416 |
| homeostatic | 9dpa | 24.00166787 | 34.55480366 | 29.27823577 | 0.527870888 |
| homeostatic | 9dpa | 343.3848348 | 288.3450973 | 315.8649661 | -0.250371655 |
| homeostatic | 9dpa | 671.4629102 | 599.9846622 | 635.7237862 | -0.162678395 |
| homeostatic | 9dpa | 80.06935175 | 59.38674858 | 69.72805017 | -0.436679949 |
| homeostatic | 9dpa | 1495.522851 | 1742.92576 | 1619.224306 | 0.221181522 |
| homeostatic | 9dpa | 31.32783596 | 26.77089445 | 29.04936521 | -0.213276877 |
| homeostatic | 9dpa | 175.7328931 | 188.9483107 | 182.3406019 | 0.103855266 |
| homeostatic | 9dpa | 42.70431605 | 7.795967814 | 25.25014193 | -2.453263102 |
| homeostatic | 9dpa | 64.20855732 | 28.72009084 | 46.46432408 | -1.15618416 |

| | | | | | |
|---|---|---|---|---|---|
| homeostatic | 9dpa | 13.63247155 | 74.41040559 | 44.02143857 | 2.449559553 |
| homeostatic | 9dpa | 17.67524704 | 40.07721695 | 28.876232 | 1.180133766 |
| homeostatic | 9dpa | 467.8667303 | 403.3212382 | 435.5939843 | -0.21573039 |
| homeostatic | 9dpa | 34786.11832 | 31348.23437 | 33067.17635 | -0.150080024 |
| homeostatic | 9dpa | 36.71813307 | 82.18586628 | 59.45199968 | 1.161047359 |
| homeostatic | 9dpa | 47.47605322 | 142.6051359 | 95.04059454 | 1.587529656 |
| homeostatic | 9dpa | 18.57988429 | 3.339331831 | 10.95960806 | -2.464262255 |
| homeostatic | 9dpa | 44.82130842 | 58.31264856 | 51.56697849 | 0.382151841 |
| homeostatic | 9dpa | 88.58442906 | 78.1401373 | 83.36228318 | -0.181974903 |
| homeostatic | 9dpa | 43.18729193 | 11.00153549 | 27.09441371 | -1.977819133 |
| homeostatic | 9dpa | 387.9101312 | 424.0179933 | 405.9640622 | 0.130752136 |
| homeostatic | 9dpa | 70.60418793 | 81.02670844 | 75.81544818 | 0.205196647 |
| homeostatic | 9dpa | 28.22595768 | 34.08479607 | 31.15537687 | 0.263095914 |
| homeostatic | 9dpa | 232.3689493 | 210.4026205 | 221.3857849 | -0.146409929 |
| homeostatic | 9dpa | 8.320029809 | 45.43556262 | 26.87779622 | 2.451024146 |
| homeostatic | 9dpa | 26.05924144 | 36.86836173 | 31.46380158 | 0.490280463 |
| homeostatic | 9dpa | 102.4435538 | 95.22997522 | 98.83676451 | -0.112218277 |
| homeostatic | 9dpa | 176.7734308 | 160.5653154 | 168.6693731 | -0.136403074 |
| homeostatic | 9dpa | 71.46488976 | 31.42181028 | 51.44335002 | -1.183274412 |
| homeostatic | 9dpa | 66.30029654 | 116.2832692 | 91.29178286 | 0.810161735 |
| homeostatic | 9dpa | 1010.55361 | 1108.458932 | 1059.506271 | 0.132709369 |
| homeostatic | 9dpa | 64.61709761 | 54.35718908 | 59.48714334 | -0.260247781 |
| homeostatic | 9dpa | 432.4814645 | 500.9812771 | 466.7313708 | 0.213226386 |
| homeostatic | 9dpa | 91.78400192 | 136.3614577 | 114.0727298 | 0.568861002 |
| homeostatic | 9dpa | 229.4392186 | 209.5518353 | 219.4955269 | -0.132649959 |
| homeostatic | 9dpa | 36.40103216 | 46.09167907 | 41.24635562 | 0.353181217 |
| homeostatic | 9dpa | 59.23039025 | 52.3560411 | 55.79321567 | -0.174417882 |
| homeostatic | 9dpa | 3.897468693 | 21.42167996 | 12.65957433 | 2.458279954 |
| homeostatic | 9dpa | 196.2340851 | 170.9653265 | 183.5997058 | -0.19353802 |
| homeostatic | 9dpa | 111.8779297 | 38.44147646 | 75.15970309 | -1.539463508 |
| homeostatic | 9dpa | 106.0684668 | 61.53943916 | 83.80395298 | -0.78312863 |
| homeostatic | 9dpa | 98.95559749 | 111.4589888 | 105.2072932 | 0.169613043 |
| homeostatic | 9dpa | 25.14901608 | 6.345225427 | 15.74712075 | -1.988434281 |
| homeostatic | 9dpa | 1092.245879 | 1350.652857 | 1221.449368 | 0.306360548 |
| homeostatic | 9dpa | 195.4486788 | 220.3299547 | 207.8893168 | 0.171705943 |
| homeostatic | 9dpa | 81.25272837 | 89.71839353 | 85.48556095 | 0.140792063 |
| homeostatic | 9dpa | 14.35874192 | 41.45274065 | 27.90574129 | 1.528555303 |
| homeostatic | 9dpa | 427.052295 | 383.3118733 | 405.1820841 | -0.156840435 |
| homeostatic | 9dpa | 2476.7888 | 2777.087763 | 2626.938282 | 0.165477171 |
| homeostatic | 9dpa | 31.20887153 | 35.81707559 | 33.51297356 | 0.206580879 |
| homeostatic | 9dpa | 110.6727641 | 145.6710125 | 128.1718883 | 0.397495781 |
| homeostatic | 9dpa | 375.1582831 | 351.42313 | 363.2907066 | -0.093019985 |
| homeostatic | 9dpa | 75.7777505 | 50.91090177 | 63.34432613 | -0.575060141 |
| homeostatic | 9dpa | 40.40446177 | 45.97570542 | 43.19008359 | 0.184748916 |
| homeostatic | 9dpa | 18.33955979 | 52.24376845 | 35.29166412 | 1.509211888 |

| | | | | | |
|---|---|---|---|---|---|
| homeostatic | 9dpa | 178.145392 | 156.6120366 | 167.3787143 | -0.181429538 |
| homeostatic | 9dpa | 17.35531719 | 25.08224557 | 21.21878138 | 0.530784327 |
| homeostatic | 9dpa | 80.80510216 | 58.62223314 | 69.71366765 | -0.463227375 |
| homeostatic | 9dpa | 2648.280214 | 2364.216333 | 2506.248273 | -0.163622581 |
| homeostatic | 9dpa | 23.61154337 | 35.892783 | 29.75216318 | 0.600504137 |
| homeostatic | 9dpa | 381.4216667 | 428.3002442 | 404.8609554 | 0.169234299 |
| homeostatic | 9dpa | 203.5975254 | 248.4966175 | 226.0470715 | 0.285992786 |
| homeostatic | 9dpa | 143.4131855 | 161.8167277 | 152.6149566 | 0.175764889 |
| homeostatic | 9dpa | 505.0676511 | 457.8985408 | 481.483096 | -0.139122387 |
| homeostatic | 9dpa | 67.67834047 | 96.15932385 | 81.91883216 | 0.509873181 |
| homeostatic | 9dpa | 43.04758442 | 19.2855301 | 31.16655726 | -1.155003175 |
| homeostatic | 9dpa | 78.27418998 | 69.21318059 | 73.74368528 | -0.183526029 |
| homeostatic | 9dpa | 27.70355679 | 9.447515617 | 18.57553621 | -1.556625847 |
| homeostatic | 9dpa | 229.0028508 | 212.5591484 | 220.7809996 | -0.115376874 |
| homeostatic | 9dpa | 35.46084029 | 15.90815185 | 25.68449607 | -1.156324082 |
| homeostatic | 9dpa | 161.0910839 | 126.7259462 | 143.908515 | -0.340951928 |
| homeostatic | 9dpa | 25.42277661 | 11.03793552 | 18.23035606 | -1.198455558 |
| homeostatic | 9dpa | 230.6945491 | 304.4769436 | 267.5857463 | 0.401382513 |
| homeostatic | 9dpa | 99.88512215 | 57.03433295 | 78.45972755 | -0.8044392 |
| homeostatic | 9dpa | 48.73389761 | 8.977175058 | 28.85553634 | -2.440269391 |
| homeostatic | 9dpa | 20.57477451 | 28.30149365 | 24.43813408 | 0.444529437 |
| homeostatic | 9dpa | 70.09973289 | 164.359789 | 117.229761 | 1.228764854 |
| homeostatic | 9dpa | 52.820889 | 13.8582271 | 33.33955805 | -1.925478125 |
| homeostatic | 9dpa | 94.45055034 | 67.14128763 | 80.79591898 | -0.491623842 |
| homeostatic | 9dpa | 31.17666482 | 21.21068227 | 26.19367354 | -0.554782664 |
| homeostatic | 9dpa | 36.72215506 | 21.37167819 | 29.04691663 | -0.783847397 |
| homeostatic | 9dpa | 36.72215506 | 21.37167819 | 29.04691663 | -0.783847397 |
| homeostatic | 9dpa | 36.72215506 | 21.37167819 | 29.04691663 | -0.783847397 |
| homeostatic | 9dpa | 70.25244004 | 57.85231665 | 64.05237834 | -0.278517237 |
| homeostatic | 9dpa | 212.6255232 | 167.9986616 | 190.3120924 | -0.339014018 |
| homeostatic | 9dpa | 278.1947134 | 263.2903786 | 270.742546 | -0.082185087 |
| homeostatic | 9dpa | 37.1731696 | 29.96672438 | 33.56994699 | -0.307127322 |
| homeostatic | 9dpa | 35.61135426 | 108.1927692 | 71.90206174 | 1.60415513 |
| homeostatic | 9dpa | 485.5279305 | 447.7873827 | 466.6576566 | -0.118175655 |
| homeostatic | 9dpa | 28.14396104 | 36.97445094 | 32.55920599 | 0.403036866 |
| homeostatic | 9dpa | 39.48622585 | 71.8165034 | 55.65136463 | 0.861906539 |
| homeostatic | 9dpa | 33.9181675 | 60.59608187 | 47.25712468 | 0.840081868 |
| homeostatic | 9dpa | 26.69678264 | 108.525926 | 67.6113543 | 2.023048815 |
| homeostatic | 9dpa | 16.86154292 | 24.28988374 | 20.57571333 | 0.533623238 |
| homeostatic | 9dpa | 129.1040811 | 43.4523113 | 86.27819619 | -1.569822638 |
| homeostatic | 9dpa | 270.4168344 | 234.8955351 | 252.6561847 | -0.205939719 |
| homeostatic | 9dpa | 92.55128085 | 81.0293562 | 86.79031852 | -0.194057252 |
| homeostatic | 9dpa | 461.5328182 | 516.3261495 | 488.9294839 | 0.161801698 |
| homeostatic | 9dpa | 346.3667701 | 309.9174913 | 328.1421307 | -0.161726064 |
| homeostatic | 9dpa | 131.3840965 | 24.36566564 | 77.87488108 | -2.431220491 |

| | | | | | |
|---|---|---|---|---|---|
| homeostatic | 9dpa | 63.27816255 | 52.29736914 | 57.78776585 | -0.284694093 |
| homeostatic | 9dpa | 89.97693566 | 109.3693605 | 99.67314808 | 0.283856037 |
| homeostatic | 9dpa | 43.88190485 | 18.18630689 | 31.03410587 | -1.275085858 |
| homeostatic | 9dpa | 45.61347482 | 39.6084433 | 42.61095906 | -0.189375857 |
| homeostatic | 9dpa | 115.1297415 | 160.24415 | 137.6869457 | 0.477120686 |
| homeostatic | 9dpa | 38.69036998 | 21.99654636 | 30.34345817 | -0.81791833 |
| homeostatic | 9dpa | 222.8201936 | 200.2639522 | 211.5420729 | -0.148333005 |
| homeostatic | 9dpa | 81.495888 | 57.66361112 | 69.57974956 | -0.490800614 |
| homeostatic | 9dpa | 513.8590897 | 583.2905806 | 548.5748352 | 0.184738812 |
| homeostatic | 9dpa | 46.87135279 | 28.08082752 | 37.47609015 | -0.736364633 |
| homeostatic | 9dpa | 29.34294394 | 7.513496619 | 18.42822028 | -1.957007738 |
| homeostatic | 9dpa | 19.86421519 | 77.44775579 | 48.65598549 | 1.962914266 |
| homeostatic | 9dpa | 13.30406411 | 39.59101718 | 26.44754065 | 1.572548992 |
| homeostatic | 9dpa | 179.4591779 | 161.0155261 | 170.237352 | -0.160556672 |
| homeostatic | 9dpa | 8.054768632 | 43.5862582 | 25.82051342 | 2.435645109 |
| homeostatic | 9dpa | 21.14299714 | 32.06236167 | 26.60267941 | 0.602610365 |
| homeostatic | 9dpa | 57.55471664 | 45.52840745 | 51.54156205 | -0.341226589 |
| homeostatic | 9dpa | 25.87688672 | 17.68954069 | 21.7832137 | -0.543480344 |
| homeostatic | 9dpa | 357.5855206 | 343.465056 | 350.5252883 | -0.064976551 |
| homeostatic | 9dpa | 22.32519937 | 65.09940162 | 43.71230049 | 1.543837269 |
| homeostatic | 9dpa | 75.65275065 | 55.42203293 | 65.53739179 | -0.445132659 |
| homeostatic | 9dpa | 711.227707 | 681.958283 | 696.592995 | -0.061675771 |
| homeostatic | 9dpa | 31.89465895 | 22.00585183 | 26.95025539 | -0.543399816 |
| homeostatic | 9dpa | 83.7199277 | 36.13485149 | 59.9273896 | -1.213475571 |
| homeostatic | 9dpa | 94.65790631 | 87.39333629 | 91.0256213 | -0.122206819 |
| homeostatic | 9dpa | 88.70299781 | 124.9863375 | 106.8446676 | 0.495672372 |
| homeostatic | 9dpa | 6928.922079 | 7291.804891 | 7110.363485 | 0.074050803 |
| homeostatic | 9dpa | 456.3590428 | 334.6777557 | 395.5183992 | -0.448666057 |
| homeostatic | 9dpa | 67.40548752 | 128.3696168 | 97.88755214 | 0.92961782 |
| homeostatic | 9dpa | 8402.87074 | 7756.783479 | 8079.82711 | -0.115401487 |
| homeostatic | 9dpa | 110.2688861 | 200.9166352 | 155.5927607 | 0.866517783 |
| homeostatic | 9dpa | 1605.378972 | 1533.592176 | 1569.485574 | -0.065112906 |
| homeostatic | 9dpa | 109.232456 | 20.30472137 | 64.76858869 | -2.428008709 |
| homeostatic | 9dpa | 22.80246397 | 45.6419247 | 34.22219434 | 0.99899425 |
| homeostatic | 9dpa | 22.80246397 | 45.6419247 | 34.22219434 | 0.99899425 |
| homeostatic | 9dpa | 22.80246397 | 45.6419247 | 34.22219434 | 0.99899425 |
| homeostatic | 9dpa | 208.3783855 | 38.81097242 | 123.5946789 | -2.425614073 |
| homeostatic | 9dpa | 27.74383881 | 19.64597265 | 23.69490573 | -0.506668658 |
| homeostatic | 9dpa | 115.0689907 | 107.1048983 | 111.0869445 | -0.101112155 |
| homeostatic | 9dpa | 101.9294616 | 169.5583347 | 135.7438982 | 0.735412878 |
| homeostatic | 9dpa | 93.62113374 | 168.6545732 | 131.1378535 | 0.848767682 |
| homeostatic | 9dpa | 15.58492113 | 44.68417099 | 30.13454606 | 1.520848059 |
| homeostatic | 9dpa | 65.85767103 | 80.68236859 | 73.27001981 | 0.289531323 |
| homeostatic | 9dpa | 389.0464849 | 369.874983 | 379.460734 | -0.069568556 |
| homeostatic | 9dpa | 647.0628992 | 787.2258922 | 717.1443957 | 0.283046743 |

| | | | | | |
|---|---|---|---|---|---|
| homeostatic | 9dpa | 46.47124439 | 85.67707103 | 66.07415771 | 0.881578404 |
| homeostatic | 9dpa | 226.3892481 | 267.0014224 | 246.6953353 | 0.239172478 |
| homeostatic | 9dpa | 28.83502479 | 64.20823112 | 46.52162795 | 1.152417404 |
| homeostatic | 9dpa | 86.8434576 | 16.19670503 | 51.52008131 | -2.424899175 |
| homeostatic | 9dpa | 133.6094002 | 124.9608337 | 129.2851169 | -0.103086704 |
| homeostatic | 9dpa | 54.22627973 | 73.04137508 | 63.6338274 | 0.42462666 |
| homeostatic | 9dpa | 68.40209263 | 91.17973821 | 79.79091542 | 0.415349416 |
| homeostatic | 9dpa | 102.567269 | 87.18042344 | 94.87384622 | -0.231520495 |
| homeostatic | 9dpa | 18.18818723 | 68.39337947 | 43.29078335 | 1.911167668 |
| homeostatic | 9dpa | 198.0182924 | 236.4742756 | 217.246284 | 0.257768533 |
| homeostatic | 9dpa | 83.62343296 | 72.29188795 | 77.95766046 | -0.208050518 |
| homeostatic | 9dpa | 666.3370872 | 738.4027774 | 702.3699323 | 0.149065632 |
| homeostatic | 9dpa | 72.8983765 | 170.8148645 | 121.8566205 | 1.228575203 |
| homeostatic | 9dpa | 29.5792392 | 39.08968159 | 34.3344604 | 0.395598968 |
| homeostatic | 9dpa | 372.7729316 | 409.5042763 | 391.1386039 | 0.139946274 |
| homeostatic | 9dpa | 1353.744347 | 1276.871909 | 1315.308128 | -0.085133148 |
| homeostatic | 9dpa | 9852.29958 | 9078.947914 | 9465.623747 | -0.11774422 |
| homeostatic | 9dpa | 58.39102809 | 65.86892428 | 62.12997619 | 0.182442096 |
| homeostatic | 9dpa | 45.65923775 | 104.7949444 | 75.22709109 | 1.198298429 |
| homeostatic | 9dpa | 58.93191317 | 74.80689411 | 66.86940364 | 0.347843652 |
| homeostatic | 9dpa | 357.3385408 | 292.1674224 | 324.7529816 | -0.292608774 |
| homeostatic | 9dpa | 48.12625694 | 55.22913783 | 51.67769738 | 0.198079764 |
| homeostatic | 9dpa | 19.89612384 | 26.06324742 | 22.97968563 | 0.399474234 |
| homeostatic | 9dpa | 19.72327421 | 44.06040604 | 31.89184012 | 1.160496714 |
| homeostatic | 9dpa | 55.29699116 | 71.70145003 | 63.4992206 | 0.377379683 |
| homeostatic | 9dpa | 158.3746142 | 122.2983594 | 140.3364868 | -0.371080881 |
| homeostatic | 9dpa | 123.5116875 | 174.334274 | 148.9229808 | 0.497318993 |
| homeostatic | 9dpa | 118.0746084 | 170.0525563 | 144.0635824 | 0.526518138 |
| homeostatic | 9dpa | 141.5915733 | 127.5369024 | 134.5642378 | -0.156249537 |
| homeostatic | 9dpa | 143.2534528 | 153.3688566 | 148.3111547 | 0.091491277 |
| homeostatic | 9dpa | 26.87185983 | 50.02287809 | 38.44736896 | 0.895293654 |
| homeostatic | 9dpa | 174.6523551 | 139.7234852 | 157.1879202 | -0.319979124 |
| homeostatic | 9dpa | 188.9371278 | 78.093564 | 133.5153459 | -1.275496241 |
| homeostatic | 9dpa | 46.72452843 | 32.91721474 | 39.82087158 | -0.501417746 |
| homeostatic | 9dpa | 34.99342353 | 20.47268242 | 27.73305298 | -0.772459159 |
| homeostatic | 9dpa | 476.1202906 | 1592.15122 | 1034.135755 | 1.74153448 |
| homeostatic | 9dpa | 59.72590661 | 67.40158574 | 63.56374617 | 0.164992009 |
| homeostatic | 9dpa | 46.94431597 | 72.74434186 | 59.84432891 | 0.62972344 |
| homeostatic | 9dpa | 53.06768235 | 66.03909511 | 59.55338873 | 0.31062658 |
| homeostatic | 9dpa | 26.15790428 | 101.1571088 | 63.65750654 | 1.949836441 |
| homeostatic | 9dpa | 60.17983763 | 32.13148492 | 46.15566127 | -0.905715462 |
| homeostatic | 9dpa | 18.03702599 | 53.60621451 | 35.82162025 | 1.572852783 |
| homeostatic | 9dpa | 112.2397406 | 61.72824883 | 86.9839947 | -0.865807022 |
| homeostatic | 9dpa | 64.74663319 | 58.13967765 | 61.44315542 | -0.146446202 |
| homeostatic | 9dpa | 54.44003838 | 80.20020508 | 67.32012173 | 0.55723001 |

| | | | | | |
|---|---|---|---|---|---|
| homeostatic | 9dpa | 152.3116425 | 87.47617476 | 119.8939086 | -0.799958862 |
| homeostatic | 9dpa | 14.09946349 | 55.66862881 | 34.88404615 | 1.981243535 |
| homeostatic | 9dpa | 63.29867713 | 69.74466447 | 66.5216708 | 0.14123995 |
| homeostatic | 9dpa | 194.3943166 | 163.4618162 | 178.9280664 | -0.249912297 |
| homeostatic | 9dpa | 7.441472771 | 29.0072757 | 18.22437423 | 1.958937299 |
| homeostatic | 9dpa | 94.8771643 | 85.00559402 | 89.94137916 | -0.169134276 |
| homeostatic | 9dpa | 13.91068526 | 39.06028583 | 26.48548555 | 1.491047481 |
| homeostatic | 9dpa | 14.85660512 | 45.22119738 | 30.03890125 | 1.604685612 |
| homeostatic | 9dpa | 258.0876285 | 223.5316597 | 240.8096441 | -0.208865638 |
| homeostatic | 9dpa | 390.0093756 | 362.8704868 | 376.4399312 | -0.108564242 |
| homeostatic | 9dpa | 79.32864673 | 93.59546327 | 86.462055 | 0.230660209 |
| homeostatic | 9dpa | 121.0476565 | 52.5457842 | 86.79672035 | -1.204392243 |
| homeostatic | 9dpa | 526.1730298 | 440.3125925 | 483.2428111 | -0.25877628 |
| homeostatic | 9dpa | 46.48832918 | 107.5738264 | 77.03107779 | 1.210757101 |
| homeostatic | 9dpa | 394.4064819 | 302.3471341 | 348.376808 | -0.385401229 |
| homeostatic | 9dpa | 40.9780681 | 28.76876888 | 34.87341849 | -0.500659417 |
| homeostatic | 9dpa | 29.74194341 | 42.14060382 | 35.94127362 | 0.496289112 |
| homeostatic | 9dpa | 12.46131756 | 24.56018048 | 18.51074902 | 0.978655524 |
| homeostatic | 9dpa | 120.7613659 | 88.13523183 | 104.4482989 | -0.458143223 |
| homeostatic | 9dpa | 2113.951233 | 1995.322894 | 2054.637063 | -0.083031438 |
| homeostatic | 9dpa | 71.63558521 | 41.52435112 | 56.57996816 | -0.789874307 |
| homeostatic | 9dpa | 26.28730893 | 14.38745027 | 20.3373796 | -0.873293273 |
| homeostatic | 9dpa | 78.29597905 | 55.09271109 | 66.69434507 | -0.510967133 |
| homeostatic | 9dpa | 72.94237331 | 102.7217569 | 87.83206511 | 0.493158642 |
| homeostatic | 9dpa | 81.77529404 | 37.24613054 | 59.51071229 | -1.132538486 |
| homeostatic | 9dpa | 12419.6149 | 11913.64665 | 12166.63077 | -0.059963272 |
| homeostatic | 9dpa | 398.8116901 | 433.372304 | 416.0919971 | 0.120959183 |
| homeostatic | 9dpa | 64.30418854 | 87.72792783 | 76.01605818 | 0.444242295 |
| homeostatic | 9dpa | 744.0503824 | 820.8084743 | 782.4294284 | 0.143358176 |
| homeostatic | 9dpa | 90.00301805 | 103.9813988 | 96.99220843 | 0.21113248 |
| homeostatic | 9dpa | 73.22848863 | 31.85835597 | 52.5434223 | -1.203390548 |
| homeostatic | 9dpa | 152.6048636 | 163.1955239 | 157.9001937 | 0.104362772 |
| homeostatic | 9dpa | 46.00509415 | 30.1313267 | 38.06821042 | -0.604564403 |
| homeostatic | 9dpa | 107.3859608 | 131.4347548 | 119.4103578 | 0.293546842 |
| homeostatic | 9dpa | 122.3296653 | 92.41838508 | 107.3740252 | -0.404645989 |
| homeostatic | 9dpa | 617.1287131 | 581.5184979 | 599.3236055 | -0.085688766 |
| homeostatic | 9dpa | 65.08332751 | 53.17663522 | 59.12998137 | -0.297349172 |
| homeostatic | 9dpa | 23.46767947 | 32.4392843 | 27.95348188 | 0.467588136 |
| homeostatic | 9dpa | 26.60583526 | 36.22940041 | 31.41761783 | 0.446889464 |
| homeostatic | 9dpa | 231.2265531 | 278.6139464 | 254.9202497 | 0.271115085 |
| homeostatic | 9dpa | 132.1884849 | 162.1076199 | 147.1480524 | 0.292123537 |
| homeostatic | 9dpa | 59.12986243 | 11.1033481 | 35.11660526 | -2.412623705 |
| homeostatic | 9dpa | 80.85207476 | 71.47224357 | 76.16215916 | -0.17295244 |
| homeostatic | 9dpa | 217.4776611 | 201.306702 | 209.3921815 | -0.112731324 |
| homeostatic | 9dpa | 8.597364135 | 32.63775245 | 20.61755829 | 1.926625202 |

| | | | | | |
|---|---|---|---|---|---|
| homeostatic | 9dpa | 55.66131669 | 47.98908699 | 51.82520184 | -0.20815936 |
| homeostatic | 9dpa | 67.93088543 | 35.74218326 | 51.83653435 | -0.923277971 |
| homeostatic | 9dpa | 15.55944307 | 46.84393452 | 31.20168879 | 1.586706162 |
| homeostatic | 9dpa | 74.34067532 | 86.4823846 | 80.41152996 | 0.223229046 |
| homeostatic | 9dpa | 31.09041988 | 41.68505281 | 36.38773634 | 0.416233803 |
| homeostatic | 9dpa | 148.9449504 | 163.9870463 | 156.4659984 | 0.144943182 |
| homeostatic | 9dpa | 31.11577148 | 8.121888547 | 19.61883001 | -1.93935386 |
| homeostatic | 9dpa | 80.6119595 | 116.2522265 | 98.43209301 | 0.528694939 |
| homeostatic | 9dpa | 26.27650011 | 9.213416507 | 17.74495831 | -1.511759491 |
| homeostatic | 9dpa | 197.5174422 | 177.8720092 | 187.6947257 | -0.158571162 |
| homeostatic | 9dpa | 42.78528489 | 34.11487222 | 38.45007856 | -0.329741872 |
| homeostatic | 9dpa | 14.74860291 | 44.55226629 | 29.6504346 | 1.59236966 |
| homeostatic | 9dpa | 71.23290491 | 64.01765997 | 67.62528244 | -0.165827424 |
| homeostatic | 9dpa | 2933.224652 | 2845.348977 | 2889.286814 | -0.044021679 |
| homeostatic | 9dpa | 175.3041236 | 217.9127541 | 196.6084389 | 0.31750189 |
| homeostatic | 9dpa | 30.13870662 | 56.39880136 | 43.26875399 | 0.901451137 |
| homeostatic | 9dpa | 28.89190114 | 14.78114856 | 21.83652485 | -0.96918597 |
| homeostatic | 9dpa | 251.5006628 | 232.2891345 | 241.8948986 | -0.105195657 |
| homeostatic | 9dpa | 4169.2216 | 4270.671376 | 4219.946488 | 0.036197881 |
| homeostatic | 9dpa | 55.35156077 | 96.03836065 | 75.69496071 | 0.794131707 |
| homeostatic | 9dpa | 145.2879849 | 203.7334806 | 174.5107328 | 0.486690276 |
| homeostatic | 9dpa | 59.28985375 | 33.42453841 | 46.35719608 | -0.82749306 |
| homeostatic | 9dpa | 33.06288504 | 14.75676217 | 23.9098236 | -1.170019477 |
| homeostatic | 9dpa | 58.78074444 | 66.30001125 | 62.54037784 | 0.169072308 |
| homeostatic | 9dpa | 74.86188468 | 26.16591795 | 50.51390132 | -1.51696926 |
| homeostatic | 9dpa | 230.9936815 | 297.5826705 | 264.288176 | 0.363870872 |
| homeostatic | 9dpa | 40.11816799 | 18.46231923 | 29.29024361 | -1.115887014 |
| homeostatic | 9dpa | 54.10731981 | 158.4636645 | 106.2854922 | 1.549650267 |
| homeostatic | 9dpa | 38.80124228 | 16.78185025 | 27.79154626 | -1.206288352 |
| homeostatic | 9dpa | 342.6589912 | 374.7225238 | 358.6907575 | 0.12884807 |
| homeostatic | 9dpa | 23.93605003 | 13.70582372 | 18.82093687 | -0.80780603 |
| homeostatic | 9dpa | 5.411980197 | 21.29238776 | 13.35218398 | 1.970886107 |
| homeostatic | 9dpa | 85.13727362 | 62.35142658 | 73.7443501 | -0.44321244 |
| homeostatic | 9dpa | 96.96830412 | 107.664154 | 102.3162291 | 0.151797921 |
| homeostatic | 9dpa | 1448.210235 | 1620.183063 | 1534.196649 | 0.162003757 |
| homeostatic | 9dpa | 26.6588969 | 47.12461611 | 36.8917565 | 0.819289024 |
| homeostatic | 9dpa | 312.7100019 | 294.7677782 | 303.7388901 | -0.085097143 |
| homeostatic | 9dpa | 184.0041103 | 78.87733694 | 131.4407236 | -1.221269088 |
| homeostatic | 9dpa | 176.4487589 | 160.1248671 | 168.286813 | -0.148891007 |
| homeostatic | 9dpa | 261.7938153 | 228.1007362 | 244.9472757 | -0.200606928 |
| homeostatic | 9dpa | 275.2975299 | 258.3305749 | 266.8140524 | -0.088962468 |
| homeostatic | 9dpa | 30.11207376 | 43.66901966 | 36.89054671 | 0.529892988 |
| homeostatic | 9dpa | 212.2825919 | 171.4086565 | 191.8456242 | -0.312448947 |
| homeostatic | 9dpa | 67.14468163 | 54.36111473 | 60.75289818 | -0.295504996 |
| homeostatic | 9dpa | 1757.078676 | 1644.356406 | 1700.717541 | -0.095569213 |

| | | | | | |
|---|---|---|---|---|---|
| homeostatic | 9dpa | 741.2704554 | 775.2436581 | 758.2570567 | 0.066346931 |
| homeostatic | 9dpa | 163.2138951 | 87.63308829 | 125.4234917 | -0.896884174 |
| homeostatic | 9dpa | 47.88398458 | 41.79995931 | 44.84197195 | -0.208020646 |
| homeostatic | 9dpa | 33.12410405 | 19.57156298 | 26.34783351 | -0.757605395 |
| homeostatic | 9dpa | 64.71781658 | 50.48425392 | 57.60103525 | -0.360972272 |
| homeostatic | 9dpa | 250.1056036 | 277.6652384 | 263.885421 | 0.148898251 |
| homeostatic | 9dpa | 148.9114582 | 174.7444614 | 161.8279598 | 0.230950576 |
| homeostatic | 9dpa | 432.3099098 | 464.1783968 | 448.2441533 | 0.099589872 |
| homeostatic | 9dpa | 88.83546977 | 63.26985332 | 76.05266154 | -0.491077894 |
| homeostatic | 9dpa | 122.5638503 | 41.44851921 | 82.00618477 | -1.562307557 |
| homeostatic | 9dpa | 124.5596862 | 139.152881 | 131.8562836 | 0.150709755 |
| homeostatic | 9dpa | 313.1261335 | 333.1378671 | 323.1320003 | 0.083270119 |
| homeostatic | 9dpa | 81.99957432 | 149.5855991 | 115.7925867 | 0.868353663 |
| homeostatic | 9dpa | 67.07283904 | 12.69045085 | 39.88164495 | -2.40243952 |
| homeostatic | 9dpa | 26.15790428 | 137.1504186 | 81.65416143 | 2.389810486 |
| homeostatic | 9dpa | 24.42685017 | 15.04952448 | 19.73818732 | -0.702590818 |
| homeostatic | 9dpa | 57.52278722 | 52.18057505 | 54.85168114 | -0.158075205 |
| homeostatic | 9dpa | 57.25228505 | 48.66769076 | 52.9599879 | -0.240685581 |
| homeostatic | 9dpa | 322.0249855 | 260.8840794 | 291.4545324 | -0.305236093 |
| homeostatic | 9dpa | 763.7731852 | 727.5824791 | 745.6778322 | -0.069737381 |
| homeostatic | 9dpa | 1267.158539 | 1224.559569 | 1245.859054 | -0.049735755 |
| homeostatic | 9dpa | 9.470965344 | 50.18904672 | 29.83000603 | 2.403725216 |
| homeostatic | 9dpa | 545.1721868 | 485.544308 | 515.3582474 | -0.166854175 |
| homeostatic | 9dpa | 41.42755261 | 50.19916416 | 45.81335838 | 0.274055368 |
| homeostatic | 9dpa | 126.2049668 | 181.5791884 | 153.8920776 | 0.524062915 |
| homeostatic | 9dpa | 490.3582342 | 449.8504606 | 470.1043474 | -0.127390565 |
| homeostatic | 9dpa | 258.1042194 | 277.2386813 | 267.6714503 | 0.098023563 |
| homeostatic | 9dpa | 16.08329427 | 28.41329183 | 22.24829305 | 0.819983114 |
| homeostatic | 9dpa | 25.54585434 | 6.448940603 | 15.99739747 | -1.988597619 |
| homeostatic | 9dpa | 145.2960779 | 79.55629123 | 112.4261846 | -0.868882233 |
| homeostatic | 9dpa | 863.5899106 | 800.9293924 | 832.2596515 | -0.109738544 |
| homeostatic | 9dpa | 51.89698862 | 41.18041748 | 46.53870305 | -0.332109372 |
| homeostatic | 9dpa | 25.53356553 | 40.4330864 | 32.98332597 | 0.668040418 |
| homeostatic | 9dpa | 12.21942098 | 27.02436115 | 19.62189106 | 1.144730026 |
| homeostatic | 9dpa | 40.30292117 | 47.13822124 | 43.72057121 | 0.211891418 |
| homeostatic | 9dpa | 352.4252721 | 326.8873368 | 339.6563044 | -0.111804001 |
| homeostatic | 9dpa | 34.00849788 | 15.26082459 | 24.63466124 | -1.161817964 |
| homeostatic | 9dpa | 128.08149 | 111.2427331 | 119.6621115 | -0.200060153 |
| homeostatic | 9dpa | 188.3012376 | 79.59035692 | 133.9457972 | -1.242599702 |
| homeostatic | 9dpa | 162.3378061 | 148.6720917 | 155.5049489 | -0.131791899 |
| homeostatic | 9dpa | 14.07458221 | 39.60254106 | 26.83856164 | 1.490614082 |
| homeostatic | 9dpa | 88.83189361 | 102.4609486 | 95.6464211 | 0.203143179 |
| homeostatic | 9dpa | 214.42902 | 229.2905171 | 221.8597686 | 0.105925673 |
| homeostatic | 9dpa | 39.14857845 | 31.0685211 | 35.10854978 | -0.346950061 |
| homeostatic | 9dpa | 77.43132456 | 69.70972667 | 73.57052562 | -0.15695391 |

| | | | | | |
|---|---|---|---|---|---|
| homeostatic | 9dpa | 13.4701937 | 29.77022823 | 21.62021096 | 1.146704889 |
| homeostatic | 9dpa | 195.1508043 | 149.080033 | 172.1154187 | -0.385246703 |
| homeostatic | 9dpa | 86.41512672 | 75.27026858 | 80.84269765 | -0.19867338 |
| homeostatic | 9dpa | 65.14536679 | 37.11716155 | 51.13126417 | -0.816133626 |
| homeostatic | 9dpa | 99.42324234 | 57.6589503 | 78.54109632 | -0.783070258 |
| homeostatic | 9dpa | 121.9665737 | 181.382657 | 151.6746153 | 0.572514798 |
| homeostatic | 9dpa | 118.2064303 | 105.6402613 | 111.9233458 | -0.166620391 |
| homeostatic | 9dpa | 36.27675272 | 19.15249431 | 27.71462351 | -0.926889315 |
| homeostatic | 9dpa | 42.58609129 | 54.17584527 | 48.38096828 | 0.353265664 |
| homeostatic | 9dpa | 403.1631251 | 438.8099285 | 420.9865268 | 0.125964895 |
| homeostatic | 9dpa | 15.98379697 | 23.1819056 | 19.58285128 | 0.52460348 |
| homeostatic | 9dpa | 86.15101238 | 50.14361224 | 68.14731231 | -0.778564954 |
| homeostatic | 9dpa | 6235.370026 | 5837.148753 | 6036.259389 | -0.094982539 |
| homeostatic | 9dpa | 26.86787546 | 36.37998354 | 31.6239295 | 0.43350424 |
| homeostatic | 9dpa | 44.05459631 | 91.03296689 | 67.5437816 | 1.044940078 |
| homeostatic | 9dpa | 43.68387393 | 31.01447019 | 37.34917206 | -0.502709129 |
| homeostatic | 9dpa | 109.4140106 | 91.13406726 | 100.2740389 | -0.272058242 |
| homeostatic | 9dpa | 115.6613319 | 39.94009152 | 77.80071173 | -1.532971077 |
| homeostatic | 9dpa | 921.38517 | 829.8207723 | 875.6029712 | -0.150889087 |
| homeostatic | 9dpa | 167.1333458 | 156.4306351 | 161.7819905 | -0.10205001 |
| homeostatic | 9dpa | 28074.31182 | 25495.32476 | 26784.81829 | -0.13895458 |
| homeostatic | 9dpa | 1222.490697 | 1116.155437 | 1169.323067 | -0.131095809 |
| homeostatic | 9dpa | 221.5448775 | 238.3124904 | 229.928684 | 0.100376088 |
| homeostatic | 9dpa | 412.8699975 | 381.6883138 | 397.2791557 | -0.116770947 |
| homeostatic | 9dpa | 355.5096453 | 321.6097932 | 338.5597193 | -0.144355266 |
| homeostatic | 9dpa | 75.47626771 | 14.35912687 | 44.91769729 | -2.390982406 |
| homeostatic | 9dpa | 52.44488423 | 58.00483689 | 55.22486056 | 0.155620123 |
| homeostatic | 9dpa | 71.75434451 | 24.82923863 | 48.29179157 | -1.532507093 |
| homeostatic | 9dpa | 55.36562552 | 98.49335754 | 76.92949153 | 0.831993735 |
| homeostatic | 9dpa | 66.13140377 | 46.13549801 | 56.13345089 | -0.51697143 |
| homeostatic | 9dpa | 758.5080948 | 810.8621901 | 784.6851425 | 0.094286285 |
| homeostatic | 9dpa | 32.55364139 | 18.03192426 | 25.29278282 | -0.85830038 |
| homeostatic | 9dpa | 185.9685641 | 206.7477922 | 196.3581781 | 0.150075406 |
| homeostatic | 9dpa | 42.29235521 | 47.12825009 | 44.71030265 | 0.153858735 |
| homeostatic | 9dpa | 31.11933386 | 39.77559023 | 35.44746204 | 0.356742098 |
| homeostatic | 9dpa | 65.30776933 | 53.56819006 | 59.43797969 | -0.2780835 |
| homeostatic | 9dpa | 1931.514243 | 1863.201331 | 1897.357787 | -0.051940109 |
| homeostatic | 9dpa | 36.71995659 | 25.37835285 | 31.04915472 | -0.536750558 |
| homeostatic | 9dpa | 193.2971454 | 83.81183512 | 138.5544903 | -1.206858393 |
| homeostatic | 9dpa | 69.60950747 | 77.13523818 | 73.37237283 | 0.155657214 |
| homeostatic | 9dpa | 63.24785547 | 16.63046646 | 39.93916096 | -1.925263438 |
| homeostatic | 9dpa | 46.38491233 | 59.20265124 | 52.79378178 | 0.348182189 |
| homeostatic | 9dpa | 751.8250469 | 719.018588 | 735.4218174 | -0.060909298 |
| homeostatic | 9dpa | 40.91202203 | 7.795967814 | 24.35399492 | -2.391557241 |
| homeostatic | 9dpa | 129.4989717 | 509.4790694 | 319.4890205 | 1.976178325 |

| | | | | | |
|---|---|---|---|---|---|
| homeostatic | 9dpa | 100.8265202 | 26.28815068 | 63.55733545 | -1.938201155 |
| homeostatic | 9dpa | 202.5026078 | 178.0762758 | 190.2894418 | -0.183007157 |
| homeostatic | 9dpa | 68.48390541 | 58.85235877 | 63.66813209 | -0.209320987 |
| homeostatic | 9dpa | 16040.26985 | 17360.2768 | 16700.27333 | 0.114093953 |
| homeostatic | 9dpa | 46.07059878 | 79.68603864 | 62.87831871 | 0.791586565 |
| homeostatic | 9dpa | 45.30865723 | 16.270406 | 30.78953162 | -1.473733494 |
| homeostatic | 9dpa | 29.97593082 | 13.46342502 | 21.71967792 | -1.151790032 |
| homeostatic | 9dpa | 30.82389919 | 26.13352817 | 28.47871368 | -0.246069224 |
| homeostatic | 9dpa | 601.4753833 | 631.2896568 | 616.3825201 | 0.073534191 |
| homeostatic | 9dpa | 31.53828592 | 26.0742017 | 28.80624381 | -0.275774266 |
| homeostatic | 9dpa | 11.73141957 | 44.70871677 | 28.22006817 | 1.930028646 |
| homeostatic | 9dpa | 149.2442867 | 64.43971404 | 106.8420004 | -1.211128294 |
| homeostatic | 9dpa | 198.7047868 | 349.0471899 | 273.8759884 | 0.812727443 |
| homeostatic | 9dpa | 53.11443687 | 151.8275767 | 102.4710068 | 1.515693592 |
| homeostatic | 9dpa | 262.6065046 | 220.2360694 | 241.421287 | -0.255330386 |
| homeostatic | 9dpa | 30.27518331 | 17.21200235 | 23.74359283 | -0.820343553 |
| homeostatic | 9dpa | 17.7317264 | 48.66012024 | 33.19592332 | 1.455451567 |
| homeostatic | 9dpa | 47.27027196 | 25.64765317 | 36.45896256 | -0.880656898 |
| homeostatic | 9dpa | 39.26626017 | 10.39033907 | 24.82829962 | -1.923847594 |
| homeostatic | 9dpa | 20.68574335 | 26.82219223 | 23.75396779 | 0.373427311 |
| homeostatic | 9dpa | 70.58904738 | 159.9914958 | 115.2902716 | 1.180009039 |
| homeostatic | 9dpa | 105.9384731 | 79.53535619 | 92.73691466 | -0.412010118 |
| homeostatic | 9dpa | 37.84997221 | 33.7003823 | 35.77517725 | -0.178380974 |
| homeostatic | 9dpa | 181.7171229 | 250.8095069 | 216.2633149 | 0.464252709 |
| homeostatic | 9dpa | 29.90462571 | 36.81007297 | 33.35734934 | 0.276301721 |
| homeostatic | 9dpa | 10.44575909 | 31.55994649 | 21.00285279 | 1.594242494 |
| homeostatic | 9dpa | 43.78788877 | 8.348329577 | 26.06810917 | -2.385907969 |
| homeostatic | 9dpa | 15.80837466 | 35.9560071 | 25.88219088 | 1.180095607 |
| homeostatic | 9dpa | 637.5359263 | 511.0594192 | 574.2976727 | -0.319485609 |
| homeostatic | 9dpa | 156.6480169 | 177.6634857 | 167.1557513 | 0.180680686 |
| homeostatic | 9dpa | 135.1791203 | 46.45092762 | 90.81502397 | -1.543067835 |
| homeostatic | 9dpa | 120.6510512 | 147.1920221 | 133.9215366 | 0.288295187 |
| homeostatic | 9dpa | 51.17603267 | 18.1801936 | 34.67811313 | -1.4917362 |
| homeostatic | 9dpa | 925.6463518 | 1616.051527 | 1270.848939 | 0.803825089 |
| homeostatic | 9dpa | 42.08928303 | 50.19600404 | 46.14264354 | 0.262882988 |
| homeostatic | 9dpa | 47.58140279 | 35.30117098 | 41.44128688 | -0.416763806 |
| homeostatic | 9dpa | 134.5914642 | 183.7138517 | 159.1526579 | 0.448607121 |
| homeostatic | 9dpa | 34.99876526 | 24.89665504 | 29.94771015 | -0.497983854 |
| homeostatic | 9dpa | 161.0793722 | 280.8676482 | 220.9735102 | 0.801732105 |
| homeostatic | 9dpa | 47.47952981 | 26.49207832 | 36.98580407 | -0.845879407 |
| homeostatic | 9dpa | 56.30823421 | 24.38826675 | 40.34825048 | -1.203972059 |
| homeostatic | 9dpa | 27.45605262 | 39.07830069 | 33.26717666 | 0.508404002 |
| homeostatic | 9dpa | 48.26022991 | 32.62244025 | 40.44133508 | -0.566924324 |
| homeostatic | 9dpa | 34.52154053 | 48.95604294 | 41.73879173 | 0.505246558 |
| homeostatic | 9dpa | 53.83491972 | 67.9635697 | 60.89924471 | 0.334430553 |

| | | | | | |
|---|---|---|---|---|---|
| homeostatic | 9dpa | 27.37471388 | 21.78480108 | 24.57975748 | -0.320647574 |
| homeostatic | 9dpa | 124.6459371 | 99.47671896 | 112.061328 | -0.331794268 |
| homeostatic | 9dpa | 20.51039934 | 28.70727842 | 24.60883888 | 0.483184258 |
| homeostatic | 9dpa | 406.1012021 | 385.1215329 | 395.6113675 | -0.075175893 |
| homeostatic | 9dpa | 57.43639056 | 39.8060759 | 48.62123323 | -0.527257142 |
| homeostatic | 9dpa | 885.0518774 | 818.0534114 | 851.5526444 | -0.114331408 |
| homeostatic | 9dpa | 85.87711133 | 100.8662694 | 93.37169034 | 0.235138563 |
| homeostatic | 9dpa | 42.97709082 | 35.59508968 | 39.28609025 | -0.266607863 |
| homeostatic | 9dpa | 113.0181943 | 144.2035125 | 128.6108534 | 0.354203566 |
| homeostatic | 9dpa | 646.859122 | 695.9055847 | 671.3823534 | 0.108370266 |
| homeostatic | 9dpa | 30.60468612 | 7.840807456 | 19.22274679 | -1.965903911 |
| homeostatic | 9dpa | 497.7210027 | 426.9592125 | 462.3401076 | -0.221489851 |
| homeostatic | 9dpa | 74.3930408 | 58.83026112 | 66.61165096 | -0.337212705 |
| homeostatic | 9dpa | 92.17117404 | 32.15984432 | 62.16550918 | -1.5189272 |
| homeostatic | 9dpa | 45.69518934 | 53.12709728 | 49.41114331 | 0.210733932 |
| homeostatic | 9dpa | 475.5342203 | 451.205098 | 463.3696592 | -0.076760392 |
| homeostatic | 9dpa | 40.20800744 | 89.78115981 | 64.99458363 | 1.158979537 |
| homeostatic | 9dpa | 39.43102685 | 66.35963066 | 52.89532876 | 0.751760555 |
| homeostatic | 9dpa | 125.406146 | 111.6675671 | 118.5368565 | -0.170949581 |
| homeostatic | 9dpa | 24.30745173 | 13.06083825 | 18.68414499 | -0.900709572 |
| homeostatic | 9dpa | 142.6426954 | 187.9881896 | 165.3154425 | 0.398053945 |
| homeostatic | 9dpa | 12.51961673 | 65.04821467 | 38.7839157 | 2.378097772 |
| homeostatic | 9dpa | 85.60933854 | 73.29415843 | 79.45174848 | -0.22530398 |
| homeostatic | 9dpa | 26.88434026 | 6.836500477 | 16.86042037 | -1.980504479 |
| homeostatic | 9dpa | 24.14287456 | 55.97492678 | 40.05890067 | 1.213970524 |
| homeostatic | 9dpa | 219.5163665 | 237.7387371 | 228.6275518 | 0.11191766 |
| homeostatic | 9dpa | 17.49565215 | 50.13850753 | 33.81707984 | 1.520718021 |
| homeostatic | 9dpa | 24.74256352 | 14.25426437 | 19.49841394 | -0.792897652 |
| homeostatic | 9dpa | 21682.166 | 18379.54355 | 20030.85477 | -0.238409695 |
| homeostatic | 9dpa | 24.2275194 | 17.24884907 | 20.73818423 | -0.492977538 |
| homeostatic | 9dpa | 61.61593242 | 35.83271146 | 48.72432194 | -0.778104156 |
| homeostatic | 9dpa | 5.862978547 | 30.66163341 | 18.26230598 | 2.382580933 |
| homeostatic | 9dpa | 10.62548992 | 23.7292494 | 17.17736966 | 1.157528607 |
| homeostatic | 9dpa | 134.5797094 | 96.06914335 | 115.3244264 | -0.488600252 |
| homeostatic | 9dpa | 242.3333984 | 224.6717773 | 233.5025879 | -0.11005565 |
| homeostatic | 9dpa | 92.41309614 | 102.8417011 | 97.62739863 | 0.157405016 |
| homeostatic | 9dpa | 42.44146252 | 32.83135331 | 37.63640792 | -0.359475151 |
| homeostatic | 9dpa | 26.22757274 | 59.37573571 | 42.80165422 | 1.179993335 |
| homeostatic | 9dpa | 40.89389312 | 7.86807953 | 24.38098633 | -2.378650015 |
| homeostatic | 9dpa | 53673.86099 | 48011.19936 | 50842.53017 | -0.16085585 |
| homeostatic | 9dpa | 36.57307506 | 16.24946898 | 26.41127202 | -1.173052674 |
| homeostatic | 9dpa | 34.42169764 | 28.23938262 | 31.33054013 | -0.278068538 |
| homeostatic | 9dpa | 81.63686184 | 64.57010946 | 73.10348565 | -0.343719313 |
| homeostatic | 9dpa | 181.8547368 | 148.1026714 | 164.9787041 | -0.301028729 |
| homeostatic | 9dpa | 27.82137051 | 79.91732989 | 53.8693502 | 1.523048511 |

| | | | | | |
|---|---|---|---|---|---|
| homeostatic | 9dpa | 152.4196933 | 110.7531882 | 131.5864408 | -0.465861314 |
| homeostatic | 9dpa | 74.28316952 | 63.78047005 | 69.03181978 | -0.205080819 |
| homeostatic | 9dpa | 122.4925699 | 54.25685584 | 88.37471288 | -1.174526635 |
| homeostatic | 9dpa | 268.0407677 | 221.3702588 | 244.7055133 | -0.275106527 |
| homeostatic | 9dpa | 6.431798435 | 25.53071253 | 15.98125548 | 1.984897138 |
| homeostatic | 9dpa | 409.9040923 | 340.5403863 | 375.2222393 | -0.26649167 |
| homeostatic | 9dpa | 62.07751392 | 91.50031469 | 76.7889143 | 0.560071787 |
| homeostatic | 9dpa | 554.5850214 | 671.2550655 | 612.9200434 | 0.274244572 |
| homeostatic | 9dpa | 72.83100655 | 60.24206605 | 66.5365363 | -0.284399251 |
| homeostatic | 9dpa | 306.4686687 | 330.5803275 | 318.5244981 | 0.107136648 |
| homeostatic | 9dpa | 497.3045015 | 449.5392175 | 473.4218595 | -0.147515557 |
| homeostatic | 9dpa | 170.7352724 | 156.6607053 | 163.6979889 | -0.118821101 |
| homeostatic | 9dpa | 867.4923244 | 831.5335875 | 849.512956 | -0.058205312 |
| homeostatic | 9dpa | 132.3025802 | 94.57544663 | 113.4390134 | -0.485461857 |
| homeostatic | 9dpa | 50.22833691 | 60.95185724 | 55.59009708 | 0.272456363 |
| homeostatic | 9dpa | 197.7000393 | 235.8181143 | 216.7590768 | 0.255063994 |
| homeostatic | 9dpa | 47.21956456 | 60.9736031 | 54.09658383 | 0.372644684 |
| homeostatic | 9dpa | 137.2781205 | 121.8478678 | 129.5629941 | -0.182593567 |
| homeostatic | 9dpa | 16.47174692 | 24.5938688 | 20.53280786 | 0.574225044 |
| homeostatic | 9dpa | 278.1778242 | 305.8778149 | 292.0278196 | 0.13194539 |
| homeostatic | 9dpa | 68.34477875 | 60.3465377 | 64.34565822 | -0.169223478 |
| homeostatic | 9dpa | 168.0029836 | 131.6928379 | 149.8479108 | -0.347090153 |
| homeostatic | 9dpa | 101.9703611 | 56.7744968 | 79.37242896 | -0.842981867 |
| homeostatic | 9dpa | 84.53863265 | 112.6219194 | 98.58027601 | 0.417410665 |
| homeostatic | 9dpa | 26.12299197 | 47.88612405 | 37.00455801 | 0.878293791 |
| homeostatic | 9dpa | 383.3334701 | 405.8202357 | 394.5768529 | 0.083762286 |
| homeostatic | 9dpa | 106.5013562 | 71.21329084 | 88.85732352 | -0.57627626 |
| homeostatic | 9dpa | 48.15964852 | 12.83512474 | 30.49738663 | -1.912019556 |
| homeostatic | 9dpa | 87.48086261 | 74.08206966 | 80.78146614 | -0.247032534 |
| homeostatic | 9dpa | 26.41525776 | 58.2134434 | 42.31435058 | 1.140133687 |
| homeostatic | 9dpa | 63.05162751 | 28.77384416 | 45.91273584 | -1.134565043 |
| homeostatic | 9dpa | 149.9260313 | 188.7754151 | 169.3507232 | 0.331092131 |
| homeostatic | 9dpa | 44.12936971 | 38.66548928 | 41.39742949 | -0.194831698 |
| homeostatic | 9dpa | 178.2677483 | 160.6570956 | 169.462422 | -0.141920966 |
| homeostatic | 9dpa | 68.60728486 | 92.00886775 | 80.30807631 | 0.422062668 |
| homeostatic | 9dpa | 44.60496109 | 62.83266086 | 53.71881098 | 0.498157573 |
| homeostatic | 9dpa | 29.93832614 | 43.77254345 | 36.85543479 | 0.546628339 |
| homeostatic | 9dpa | 33.87172177 | 6.51169707 | 20.19170942 | -2.372260774 |
| homeostatic | 9dpa | 135.9198425 | 253.6394654 | 194.7796539 | 0.900436118 |
| homeostatic | 9dpa | 195.0929834 | 258.5114019 | 226.8021926 | 0.404699985 |
| homeostatic | 9dpa | 14.03088729 | 72.38532165 | 43.20810447 | 2.366630593 |
| homeostatic | 9dpa | 28.0463085 | 48.43331711 | 38.23981281 | 0.7873933 |
| homeostatic | 9dpa | 52.72000944 | 10.18496208 | 31.45248576 | -2.367744729 |
| homeostatic | 9dpa | 31.81713409 | 36.94023285 | 34.37868347 | 0.204586642 |
| homeostatic | 9dpa | 49.26364038 | 9.517095717 | 29.39036805 | -2.367437523 |

| | | | | | |
|---|---|---|---|---|---|
| homeostatic | 9dpa | 101.1967221 | 85.79909782 | 93.49790994 | -0.228290614 |
| homeostatic | 9dpa | 23.10928658 | 64.21935855 | 43.66432257 | 1.473791281 |
| homeostatic | 9dpa | 43.99727718 | 29.3243066 | 36.66079189 | -0.590836936 |
| homeostatic | 9dpa | 32.82654685 | 26.53019434 | 29.6783706 | -0.304620768 |
| homeostatic | 9dpa | 81.37746372 | 112.6975302 | 97.03749695 | 0.464567517 |
| homeostatic | 9dpa | 49.64851759 | 67.82097455 | 58.73474607 | 0.445042705 |
| homeostatic | 9dpa | 52.96894756 | 38.32472452 | 45.64683604 | -0.465874116 |
| homeostatic | 9dpa | 364.6422862 | 136.5714962 | 250.6068912 | -1.41689881 |
| homeostatic | 9dpa | 117.5184493 | 98.20768081 | 107.863065 | -0.263442491 |
| homeostatic | 9dpa | 89.27556958 | 97.92551475 | 93.60054217 | 0.139639107 |
| homeostatic | 9dpa | 100.161337 | 83.75829056 | 91.95981378 | -0.252505437 |
| homeostatic | 9dpa | 53.13881768 | 272.8316646 | 162.9852411 | 2.360202805 |
| homeostatic | 9dpa | 92.91909398 | 130.0297847 | 111.4744394 | 0.481338156 |
| homeostatic | 9dpa | 5.286060397 | 27.32771618 | 16.30688829 | 2.371950282 |
| homeostatic | 9dpa | 156.451999 | 144.4308284 | 150.4414137 | -0.115966852 |
| homeostatic | 9dpa | 1585.550052 | 1736.939885 | 1661.244968 | 0.130644883 |
| homeostatic | 9dpa | 68.78447292 | 18.53329166 | 43.65888229 | -1.88851158 |
| homeostatic | 9dpa | 68.78447292 | 18.53329166 | 43.65888229 | -1.88851158 |
| homeostatic | 9dpa | 86.94909958 | 40.14313636 | 63.54611797 | -1.113880448 |
| homeostatic | 9dpa | 56.12532055 | 50.48301974 | 53.30417015 | -0.157988312 |
| homeostatic | 9dpa | 116.6595286 | 41.01399409 | 78.83676136 | -1.508211385 |
| homeostatic | 9dpa | 34.29929011 | 15.70732307 | 25.00330659 | -1.126109857 |
| homeostatic | 9dpa | 223.6233389 | 237.980686 | 230.8020124 | 0.093894337 |
| homeostatic | 9dpa | 30.75186024 | 11.00153549 | 20.87669787 | -1.491544551 |
| homeostatic | 9dpa | 51.4213453 | 92.44156809 | 71.9314567 | 0.847090419 |
| homeostatic | 9dpa | 4.735482672 | 24.56727359 | 14.65137813 | 2.371716794 |
| homeostatic | 9dpa | 311.9814371 | 293.5700495 | 302.7757433 | -0.087763554 |
| homeostatic | 9dpa | 44.80914225 | 39.45328749 | 42.13121487 | -0.19455536 |
| homeostatic | 9dpa | 280.6675031 | 255.0563425 | 267.8619228 | -0.136942115 |
| homeostatic | 9dpa | 94.46321493 | 107.4870542 | 100.9751346 | 0.186730652 |
| homeostatic | 9dpa | 106.4841546 | 20.78067815 | 63.63241638 | -2.359139373 |
| homeostatic | 9dpa | 75.36903719 | 84.1709963 | 79.77001675 | 0.146304915 |
| homeostatic | 9dpa | 74.20991683 | 19.44923868 | 46.82957776 | -1.931065942 |
| homeostatic | 9dpa | 24.88632716 | 31.7142458 | 28.30028648 | 0.344381449 |
| homeostatic | 9dpa | 31.99504836 | 8.515296168 | 20.25517226 | -1.901767277 |
| homeostatic | 9dpa | 33.1351155 | 72.21545037 | 52.67528293 | 1.123640398 |
| homeostatic | 9dpa | 641.5347075 | 597.1794303 | 619.3570689 | -0.106259084 |
| homeostatic | 9dpa | 73.71925447 | 41.70865359 | 57.71395403 | -0.825209851 |
| homeostatic | 9dpa | 10.14746287 | 52.21549513 | 31.181479 | 2.361765391 |
| homeostatic | 9dpa | 85.60876171 | 46.10245807 | 65.85560989 | -0.894926 |
| homeostatic | 9dpa | 62.94282695 | 44.36590776 | 53.65436735 | -0.50509426 |
| homeostatic | 9dpa | 33.6024419 | 43.28021937 | 38.44133063 | 0.367360491 |
| homeostatic | 9dpa | 39.91491607 | 85.55316259 | 62.73403933 | 1.098826211 |
| homeostatic | 9dpa | 20.61209182 | 34.12408532 | 27.36808857 | 0.722484736 |
| homeostatic | 9dpa | 4328.500687 | 3704.044721 | 4016.272704 | -0.2249857 |

| | | | | | |
|---|---|---|---|---|---|
| homeostatic | 9dpa | 27.68026184 | 39.74998492 | 33.71512338 | 0.521609972 |
| homeostatic | 9dpa | 12.62795379 | 64.84254441 | 38.7352491 | 2.358435684 |
| homeostatic | 9dpa | 13.25139356 | 36.59832557 | 24.92485957 | 1.46511466 |
| homeostatic | 9dpa | 71.65177948 | 157.0618491 | 114.3568143 | 1.131423084 |
| homeostatic | 9dpa | 535.7027382 | 577.1245133 | 556.4136258 | 0.107030841 |
| homeostatic | 9dpa | 113.7541923 | 123.0238173 | 118.3890048 | 0.104098495 |
| homeostatic | 9dpa | 249.2591296 | 294.1288965 | 271.694013 | 0.240281156 |
| homeostatic | 9dpa | 182.7332677 | 135.6145702 | 159.173919 | -0.426464605 |
| homeostatic | 9dpa | 252.9697604 | 365.9502031 | 309.4599817 | 0.533023235 |
| homeostatic | 9dpa | 41.07211405 | 30.31143756 | 35.69177581 | -0.435428217 |
| homeostatic | 9dpa | 170.3119727 | 153.183476 | 161.7477243 | -0.152934516 |
| homeostatic | 9dpa | 88.51208956 | 31.79132994 | 60.15170975 | -1.475410006 |
| homeostatic | 9dpa | 16.4146086 | 83.96042068 | 50.18751464 | 2.355245174 |
| homeostatic | 9dpa | 6.37868952 | 32.74510191 | 19.56189571 | 2.36205852 |
| homeostatic | 9dpa | 127.4548177 | 111.595449 | 119.5251333 | -0.197316778 |
| homeostatic | 9dpa | 173.8431479 | 186.2770032 | 180.0600756 | 0.10423679 |
| homeostatic | 9dpa | 2353.370181 | 2216.886559 | 2285.12837 | -0.085121053 |
| homeostatic | 9dpa | 2732.922955 | 3058.5237 | 2895.723328 | 0.162440969 |
| homeostatic | 9dpa | 51.34485348 | 57.65544635 | 54.50014992 | 0.163551304 |
| homeostatic | 9dpa | 1896.601153 | 1997.295808 | 1946.94848 | 0.075237644 |
| homeostatic | 9dpa | 93.26145737 | 81.82235923 | 87.5419083 | -0.184104041 |
| homeostatic | 9dpa | 276.1860954 | 256.7169805 | 266.4515379 | -0.108421659 |
| homeostatic | 9dpa | 140.7618568 | 99.65710953 | 120.2094832 | -0.498151716 |
| homeostatic | 9dpa | 132.4233639 | 165.0566898 | 148.7400269 | 0.314836284 |
| homeostatic | 9dpa | 119.0315998 | 151.963511 | 135.4975554 | 0.352606423 |
| homeostatic | 9dpa | 70.85578351 | 60.51062342 | 65.68320346 | -0.214993358 |
| homeostatic | 9dpa | 220.7831345 | 178.830888 | 199.8070112 | -0.306544992 |
| homeostatic | 9dpa | 42.80964308 | 48.07950156 | 45.44457232 | 0.169484061 |
| homeostatic | 9dpa | 424.3603483 | 398.8918647 | 411.6261065 | -0.089784718 |
| homeostatic | 9dpa | 74.16429103 | 117.6921011 | 95.92819605 | 0.66532147 |
| homeostatic | 9dpa | 160.206247 | 137.2156542 | 148.7109506 | -0.218822828 |
| homeostatic | 9dpa | 147.1598078 | 80.68887569 | 113.9243417 | -0.866744195 |
| homeostatic | 9dpa | 30.95147507 | 44.2439302 | 37.59770264 | 0.517398913 |
| homeostatic | 9dpa | 293.6722777 | 279.943043 | 286.8076604 | -0.073834556 |
| homeostatic | 9dpa | 101.208599 | 72.94866523 | 87.07863211 | -0.468630218 |
| homeostatic | 9dpa | 172.4166102 | 144.7682041 | 158.5924072 | -0.249665526 |
| homeostatic | 9dpa | 82.67555918 | 62.0101986 | 72.34287889 | -0.420309002 |
| homeostatic | 9dpa | 82.67555918 | 62.0101986 | 72.34287889 | -0.420309002 |
| homeostatic | 9dpa | 82.67555918 | 62.0101986 | 72.34287889 | -0.420309002 |
| homeostatic | 9dpa | 82.67555918 | 62.0101986 | 72.34287889 | -0.420309002 |
| homeostatic | 9dpa | 581.6308602 | 535.5662882 | 558.5985742 | -0.115372664 |
| homeostatic | 9dpa | 91.11710749 | 100.8351764 | 95.97614196 | 0.142380063 |
| homeostatic | 9dpa | 3035.44388 | 2459.124026 | 2747.283953 | -0.303838532 |
| homeostatic | 9dpa | 59.70472318 | 48.52682119 | 54.11577218 | -0.287363925 |
| homeostatic | 9dpa | 106.8659179 | 128.1966225 | 117.5312702 | 0.262603067 |

| | | | | | |
|---|---|---|---|---|---|
| homeostatic | 9dpa | 33.26868643 | 44.6770896 | 38.97288802 | 0.421427518 |
| homeostatic | 9dpa | 153.6450098 | 135.7710272 | 144.7080185 | -0.180029924 |
| homeostatic | 9dpa | 129.2348297 | 116.4737848 | 122.8543072 | -0.149097778 |
| homeostatic | 9dpa | 58.46145299 | 76.27933017 | 67.37039158 | 0.376802564 |
| homeostatic | 9dpa | 239.8169309 | 334.1955611 | 287.006246 | 0.477562866 |
| homeostatic | 9dpa | 132.6240725 | 156.7425866 | 144.6833295 | 0.240334962 |
| homeostatic | 9dpa | 53.87983147 | 44.2649337 | 49.07238259 | -0.285626179 |
| homeostatic | 9dpa | 104.7280664 | 140.2629947 | 122.4955306 | 0.421224392 |
| homeostatic | 9dpa | 9.019966995 | 46.11113715 | 27.56555207 | 2.352099363 |
| homeostatic | 9dpa | 279.2657125 | 339.5739289 | 309.4198207 | 0.280991888 |
| homeostatic | 9dpa | 267.58078 | 224.9781054 | 246.2794427 | -0.24768796 |
| homeostatic | 9dpa | 88.59621142 | 23.56010228 | 56.07815685 | -1.909142199 |
| homeostatic | 9dpa | 108.6457774 | 97.25891439 | 102.9523459 | -0.157755241 |
| homeostatic | 9dpa | 25.72686476 | 15.26065937 | 20.49376206 | -0.745436342 |
| homeostatic | 9dpa | 176.1674061 | 162.8211541 | 169.4942801 | -0.113690396 |
| homeostatic | 9dpa | 30.27117404 | 21.38956289 | 25.83036846 | -0.505571998 |
| homeostatic | 9dpa | 90.51666825 | 52.15301225 | 71.33484025 | -0.79316534 |
| homeostatic | 9dpa | 13.81475096 | 37.78161586 | 25.79818341 | 1.450073505 |
| homeostatic | 9dpa | 43.48607997 | 31.18465997 | 37.33536997 | -0.489059624 |
| homeostatic | 9dpa | 12.98141841 | 48.9736394 | 30.97752891 | 1.913954599 |
| homeostatic | 9dpa | 28.77670307 | 39.68948933 | 34.2330962 | 0.455683573 |
| homeostatic | 9dpa | 85.91154366 | 107.3126669 | 96.61210527 | 0.324290501 |
| homeostatic | 9dpa | 31854.13112 | 33691.21942 | 32772.67527 | 0.080935539 |
| homeostatic | 9dpa | 20.03138677 | 74.66226224 | 47.3468245 | 1.898526229 |
| homeostatic | 9dpa | 251.6247035 | 199.3040283 | 225.4643659 | -0.335817074 |
| homeostatic | 9dpa | 67.72101558 | 158.3674995 | 113.0442575 | 1.225162402 |
| homeostatic | 9dpa | 42.61920169 | 24.66899494 | 33.64409832 | -0.785504736 |
| homeostatic | 9dpa | 45.16268175 | 30.52809613 | 37.84538894 | -0.552234125 |
| homeostatic | 9dpa | 278.5344918 | 254.0598397 | 266.2971657 | -0.132219523 |
| homeostatic | 9dpa | 607.8568851 | 690.1752564 | 649.0160707 | 0.181493804 |
| homeostatic | 9dpa | 251.2400476 | 148.5200002 | 199.8800239 | -0.757546483 |
| homeostatic | 9dpa | 810.5599921 | 840.3266975 | 825.4433448 | 0.05593147 |
| homeostatic | 9dpa | 100.7460045 | 66.8946045 | 83.82030452 | -0.589226094 |
| homeostatic | 9dpa | 49.28589694 | 56.83445548 | 53.06017621 | 0.192400356 |
| homeostatic | 9dpa | 43.81106943 | 70.44640391 | 57.12873667 | 0.680287287 |
| homeostatic | 9dpa | 879.6345899 | 770.7325204 | 825.1835551 | -0.190225274 |
| homeostatic | 9dpa | 114.608307 | 51.3709478 | 82.9896274 | -1.157345078 |
| homeostatic | 9dpa | 252.2200468 | 96.40907436 | 174.3145606 | -1.386893063 |
| homeostatic | 9dpa | 449.8077319 | 515.3559466 | 482.5818393 | 0.195691444 |
| homeostatic | 9dpa | 30.38435136 | 23.34729299 | 26.86582217 | -0.384078386 |
| homeostatic | 9dpa | 116.6707722 | 94.46049106 | 105.5656316 | -0.311306541 |
| homeostatic | 9dpa | 26.03752138 | 31.97010266 | 29.00381202 | 0.293634285 |
| homeostatic | 9dpa | 59.5627903 | 51.78275178 | 55.67277104 | -0.204282457 |
| homeostatic | 9dpa | 272.8253217 | 158.2801516 | 215.5527366 | -0.784840966 |
| homeostatic | 9dpa | 39.47396166 | 32.54100211 | 36.00748189 | -0.267952683 |

| | | | | | |
|---|---|---|---|---|---|
| homeostatic | 9dpa | 920.1899482 | 878.23457 | 899.2122591 | -0.064145897 |
| homeostatic | 9dpa | 109.6217899 | 96.21714691 | 102.9194684 | -0.189005943 |
| homeostatic | 9dpa | 19.59970252 | 53.21116845 | 36.40543549 | 1.440785253 |
| homeostatic | 9dpa | 92.74709134 | 53.28143872 | 73.01426503 | -0.798007966 |
| homeostatic | 9dpa | 5283.016914 | 5738.46079 | 5510.738852 | 0.119653621 |
| homeostatic | 9dpa | 8.052371055 | 18.45860093 | 13.25548599 | 1.191097786 |
| homeostatic | 9dpa | 83.57974733 | 16.49758611 | 50.03866672 | -2.341343651 |
| homeostatic | 9dpa | 1453.577631 | 1602.689132 | 1528.133381 | 0.141817848 |
| homeostatic | 9dpa | 80.77305854 | 88.88915356 | 84.83110605 | 0.141715208 |
| homeostatic | 9dpa | 182.0318656 | 217.1992764 | 199.615571 | 0.250959963 |
| homeostatic | 9dpa | 12469.60315 | 13294.33066 | 12881.96691 | 0.092576643 |
| homeostatic | 9dpa | 159.610774 | 145.7029584 | 152.6568662 | -0.130687611 |
| homeostatic | 9dpa | 126.2860067 | 151.4619754 | 138.8739911 | 0.266437759 |
| homeostatic | 9dpa | 128.7391092 | 71.20733712 | 99.97322318 | -0.854678983 |
| homeostatic | 9dpa | 209.9672194 | 171.4320656 | 190.6996425 | -0.296443534 |
| homeostatic | 9dpa | 144.2819036 | 64.117602 | 104.1997528 | -1.170135106 |
| homeostatic | 9dpa | 150.2252559 | 166.2241221 | 158.224689 | 0.141443919 |
| homeostatic | 9dpa | 107.4826486 | 123.6798296 | 115.5812391 | 0.209413918 |
| homeostatic | 9dpa | 34.77602785 | 28.12407678 | 31.45005232 | -0.322684035 |
| homeostatic | 9dpa | 24.60053127 | 68.22591676 | 46.41322401 | 1.472796182 |
| homeostatic | 9dpa | 46.00550908 | 16.85145271 | 31.4284809 | -1.448058295 |
| homeostatic | 9dpa | 130.8709418 | 114.1772159 | 122.5240788 | -0.195909894 |
| homeostatic | 9dpa | 12.3438904 | 33.6670916 | 23.005491 | 1.445705951 |
| homeostatic | 9dpa | 88.90042947 | 72.38154676 | 80.64098811 | -0.297875836 |
| homeostatic | 9dpa | 22.35573447 | 14.21169663 | 18.28371555 | -0.657481128 |
| homeostatic | 9dpa | 507.4967078 | 345.8054237 | 426.6510658 | -0.553975542 |
| homeostatic | 9dpa | 193.6708969 | 169.2104085 | 181.4406527 | -0.189496693 |
| homeostatic | 9dpa | 30.07509832 | 15.9479308 | 23.01151456 | -0.912651647 |
| homeostatic | 9dpa | 6728.429414 | 7140.484331 | 6934.456873 | 0.086195477 |
| homeostatic | 9dpa | 94.87109998 | 33.20504891 | 64.03807444 | -1.513641918 |
| homeostatic | 9dpa | 40.07726592 | 68.10423686 | 54.09075139 | 0.765724309 |
| homeostatic | 9dpa | 251.6003083 | 232.5823182 | 242.0913132 | -0.110883339 |
| homeostatic | 9dpa | 64.08893724 | 47.82999817 | 55.9594677 | -0.416882023 |
| homeostatic | 9dpa | 1430.955016 | 1508.698901 | 1469.826958 | 0.077178217 |
| homeostatic | 9dpa | 73.02742802 | 80.61583256 | 76.82163029 | 0.136159381 |
| homeostatic | 9dpa | 60.46135791 | 70.92525186 | 65.69330488 | 0.219054857 |
| homeostatic | 9dpa | 257.3279234 | 290.777881 | 274.0529022 | 0.174265741 |
| homeostatic | 9dpa | 33.94207203 | 171.2337323 | 102.5879022 | 2.335175766 |
| homeostatic | 9dpa | 217.7408116 | 165.2620367 | 191.5014242 | -0.398664359 |
| homeostatic | 9dpa | 1293.99277 | 1195.266269 | 1244.629519 | -0.11488678 |
| homeostatic | 9dpa | 16.56662192 | 47.34246096 | 31.95454144 | 1.515430651 |
| homeostatic | 9dpa | 8.117970295 | 41.20241835 | 24.66019432 | 2.341424085 |
| homeostatic | 9dpa | 75.54709569 | 69.39334011 | 72.4702179 | -0.119418649 |
| homeostatic | 9dpa | 84.6966536 | 71.10460324 | 77.90062842 | -0.246150185 |
| homeostatic | 9dpa | 235.477135 | 187.3663695 | 211.4217522 | -0.328779153 |

| | | | | | |
|---|---|---|---|---|---|
| homeostatic | 9dpa | 12.54889884 | 27.38749446 | 19.96819665 | 1.126463309 |
| homeostatic | 9dpa | 152.211943 | 606.4282405 | 379.3200918 | 1.994034574 |
| homeostatic | 9dpa | 152.211943 | 606.4282405 | 379.3200918 | 1.994034574 |
| homeostatic | 9dpa | 152.211943 | 606.4282405 | 379.3200918 | 1.994034574 |
| homeostatic | 9dpa | 152.211943 | 606.4282405 | 379.3200918 | 1.994034574 |
| homeostatic | 9dpa | 368.3674548 | 424.0793668 | 396.2234108 | 0.202862295 |
| homeostatic | 9dpa | 78.15888954 | 28.01778598 | 53.08833776 | -1.478063917 |
| homeostatic | 9dpa | 468.9371613 | 533.1728356 | 501.0549984 | 0.185104684 |
| homeostatic | 9dpa | 78.71716158 | 15.59193563 | 47.1545486 | -2.335810016 |
| homeostatic | 9dpa | 26.30904323 | 9.137124615 | 17.72308392 | -1.527093182 |
| homeostatic | 9dpa | 54.73643561 | 67.59745485 | 61.16694523 | 0.304393639 |
| homeostatic | 9dpa | 36.37637447 | 183.2958085 | 109.8360915 | 2.333055628 |
| homeostatic | 9dpa | 128.5874895 | 110.6842425 | 119.635866 | -0.218636862 |
| homeostatic | 9dpa | 198.6845974 | 240.1537286 | 219.419163 | 0.271954033 |
| homeostatic | 9dpa | 57.3274075 | 47.11678345 | 52.22209547 | -0.273534027 |
| homeostatic | 9dpa | 72.00769815 | 32.16418374 | 52.08594095 | -1.157816411 |
| homeostatic | 9dpa | 167.060508 | 198.0104814 | 182.5354947 | 0.245834776 |
| homeostatic | 9dpa | 35.87957853 | 44.72276597 | 40.30117225 | 0.309395924 |
| homeostatic | 9dpa | 43.32102939 | 16.03062988 | 29.67582964 | -1.431609675 |
| homeostatic | 9dpa | 17.74939692 | 89.48377223 | 53.61658458 | 2.334089865 |
| homeostatic | 9dpa | 1652.735473 | 1475.173237 | 1563.954355 | -0.164900682 |
| homeostatic | 9dpa | 49.17717868 | 17.57294577 | 33.37506222 | -1.48473573 |
| homeostatic | 9dpa | 422.511673 | 330.900214 | 376.7059435 | -0.351746748 |
| homeostatic | 9dpa | 65.1429548 | 142.2369986 | 103.6899767 | 1.126325665 |
| homeostatic | 9dpa | 581.3037918 | 552.9346311 | 567.1192115 | -0.072868894 |
| homeostatic | 9dpa | 33.44553422 | 24.05232068 | 28.74892745 | -0.485146423 |
| homeostatic | 9dpa | 414.0016723 | 307.0734853 | 360.5375788 | -0.430614911 |
| homeostatic | 9dpa | 63.30978925 | 46.90401363 | 55.10690144 | -0.427777178 |
| homeostatic | 9dpa | 58.74041038 | 73.29228669 | 66.01634853 | 0.315824634 |
| homeostatic | 9dpa | 105.0452405 | 36.09710765 | 70.57117408 | -1.540184514 |
| homeostatic | 9dpa | 34.02697666 | 95.41068887 | 64.71883276 | 1.486854411 |
| homeostatic | 9dpa | 2401.839293 | 2307.40177 | 2354.620531 | -0.057909328 |
| homeostatic | 9dpa | 84.12666168 | 122.9193407 | 103.5230012 | 0.545875388 |
| homeostatic | 9dpa | 85.27127485 | 155.5453311 | 120.408303 | 0.866442347 |
| homeostatic | 9dpa | 485.3611308 | 406.4296724 | 445.8954016 | -0.254832398 |
| homeostatic | 9dpa | 59.37364747 | 35.64992283 | 47.51178515 | -0.730749578 |
| homeostatic | 9dpa | 1438.079775 | 1557.14745 | 1497.613613 | 0.114563109 |
| homeostatic | 9dpa | 45.10349508 | 77.90702654 | 61.50526081 | 0.787676165 |
| homeostatic | 9dpa | 187.7371394 | 150.9867321 | 169.3619358 | -0.312313988 |
| homeostatic | 9dpa | 689.3030034 | 724.3764236 | 706.8397135 | 0.070825945 |
| homeostatic | 9dpa | 96.61837998 | 88.23995696 | 92.42916847 | -0.137473067 |
| homeostatic | 9dpa | 74.76392601 | 90.23146705 | 82.49769653 | 0.261287184 |
| homeostatic | 9dpa | 9.613756109 | 48.53147002 | 29.07261306 | 2.335346274 |
| homeostatic | 9dpa | 746.2296167 | 817.040396 | 781.6350064 | 0.131446106 |
| homeostatic | 9dpa | 41.85917644 | 63.54724839 | 52.70321241 | 0.602685681 |

| | | | | | |
|---|---|---|---|---|---|
| homeostatic | 9dpa | 27.55174353 | 40.48125589 | 34.01649971 | 0.566979169 |
| homeostatic | 9dpa | 73.97588623 | 87.20967193 | 80.59277908 | 0.239282574 |
| homeostatic | 9dpa | 76.1641468 | 85.62852002 | 80.89633341 | 0.170589025 |
| homeostatic | 9dpa | 23.93077811 | 10.28474056 | 17.10775934 | -1.215794657 |
| homeostatic | 9dpa | 207.760436 | 172.6198149 | 190.1901255 | -0.271149016 |
| homeostatic | 9dpa | 56.24526398 | 83.18051177 | 69.71288788 | 0.563139522 |
| homeostatic | 9dpa | 143.7361475 | 159.3408336 | 151.5384906 | 0.152840256 |
| homeostatic | 9dpa | 124.2239437 | 134.7292955 | 129.4766196 | 0.119728951 |
| homeostatic | 9dpa | 32.19326161 | 6.344730478 | 19.26899604 | -2.336439156 |
| homeostatic | 9dpa | 97.39864959 | 126.1203578 | 111.7595037 | 0.373002963 |
| homeostatic | 9dpa | 8.05940608 | 31.04175415 | 19.55058012 | 1.943482678 |
| homeostatic | 9dpa | 177.7346022 | 197.4694431 | 187.6020226 | 0.148340939 |
| homeostatic | 9dpa | 127.9181433 | 172.0669052 | 149.9925243 | 0.425976254 |
| homeostatic | 9dpa | 6.955342628 | 35.06680111 | 21.01107187 | 2.335198141 |
| homeostatic | 9dpa | 35.99357506 | 23.50421699 | 29.74889603 | -0.612933 |
| homeostatic | 9dpa | 1008.864474 | 918.7331707 | 963.7988224 | -0.136721461 |
| homeostatic | 9dpa | 2090.466239 | 2216.700414 | 2153.583326 | 0.085166512 |
| homeostatic | 9dpa | 725.9809044 | 567.8504956 | 646.9157 | -0.35454061 |
| homeostatic | 9dpa | 467.2731371 | 419.9310095 | 443.6020733 | -0.155149073 |
| homeostatic | 9dpa | 54.95777437 | 191.8533046 | 123.4055395 | 1.803586373 |
| homeostatic | 9dpa | 11.12854821 | 40.90064995 | 26.01459908 | 1.878823539 |
| homeostatic | 9dpa | 151.676031 | 138.7998549 | 145.237943 | -0.123173247 |
| homeostatic | 9dpa | 573.4311759 | 593.8303201 | 583.630748 | 0.049564856 |
| homeostatic | 9dpa | 192.9082419 | 145.547015 | 169.2276285 | -0.405424759 |
| homeostatic | 9dpa | 178.7722048 | 349.7042491 | 264.2382269 | 0.967931375 |
| homeostatic | 9dpa | 28.63930344 | 79.94726103 | 54.29328224 | 1.48219458 |
| homeostatic | 9dpa | 47.57622526 | 38.95893863 | 43.26758194 | -0.275343076 |
| homeostatic | 9dpa | 31.73274664 | 38.39542736 | 35.064087 | 0.274322851 |
| homeostatic | 9dpa | 42.98778654 | 28.88393763 | 35.93586208 | -0.569225442 |
| homeostatic | 9dpa | 500.2580453 | 467.1792842 | 483.7186648 | -0.097181409 |
| homeostatic | 9dpa | 83.63900638 | 138.7917699 | 111.2153881 | 0.730684969 |
| homeostatic | 9dpa | 497.7636164 | 351.6439111 | 424.7037638 | -0.5023684 |
| homeostatic | 9dpa | 731.9730416 | 791.6913535 | 761.8321975 | 0.112914283 |
| homeostatic | 9dpa | 53.90215361 | 40.41411944 | 47.15813653 | -0.427392806 |
| homeostatic | 9dpa | 73.13121154 | 124.7682753 | 98.94974341 | 0.769510822 |
| homeostatic | 9dpa | 29.72282098 | 38.81350615 | 34.26816357 | 0.37606348 |
| homeostatic | 9dpa | 406.9724448 | 301.7374951 | 354.3549699 | -0.432065607 |
| homeostatic | 9dpa | 25.73458813 | 32.28163547 | 29.0081118 | 0.31981823 |
| homeostatic | 9dpa | 22.85959924 | 40.70914941 | 31.78437432 | 0.827028698 |
| homeostatic | 9dpa | 77.37279908 | 94.68709683 | 86.02994796 | 0.29727721 |
| homeostatic | 9dpa | 42.98827976 | 77.45722263 | 60.22275119 | 0.850488648 |
| homeostatic | 9dpa | 255.4030005 | 228.405335 | 241.9041677 | -0.159097893 |
| homeostatic | 9dpa | 76.14088004 | 89.66904556 | 82.9049628 | 0.237877653 |
| homeostatic | 9dpa | 29.5447248 | 10.58463545 | 20.06468013 | -1.473665236 |
| homeostatic | 9dpa | 65.61172556 | 49.40754975 | 57.50963766 | -0.406169582 |

| | | | | | |
|---|---|---|---|---|---|
| homeostatic | 9dpa | 1293.202672 | 1396.978482 | 1345.090577 | 0.112058589 |
| homeostatic | 9dpa | 37.86591674 | 106.8245932 | 72.34525497 | 1.495503213 |
| homeostatic | 9dpa | 42.571243 | 49.8607409 | 46.21599195 | 0.229946382 |
| homeostatic | 9dpa | 100.5725031 | 45.67393949 | 73.12322128 | -1.138646129 |
| homeostatic | 9dpa | 184.7117971 | 36.97738317 | 110.8445901 | -2.321620144 |
| homeostatic | 9dpa | 21.64902206 | 31.96751292 | 26.80826749 | 0.555702766 |
| homeostatic | 9dpa | 73.67583284 | 14.72092299 | 44.19837792 | -2.324028079 |
| homeostatic | 9dpa | 32.30741622 | 11.68766141 | 21.99753881 | -1.45831389 |
| homeostatic | 9dpa | 1252.92884 | 991.6416837 | 1122.285262 | -0.337379363 |
| homeostatic | 9dpa | 53.39356528 | 115.7297336 | 84.56164945 | 1.11579797 |
| homeostatic | 9dpa | 70.65497416 | 97.180036 | 83.91750508 | 0.460858793 |
| homeostatic | 9dpa | 453.1193019 | 420.9029453 | 437.0111236 | -0.10688362 |
| homeostatic | 9dpa | 439.481721 | 416.8151026 | 428.1484118 | -0.078249913 |
| homeostatic | 9dpa | 164.6521476 | 145.1413335 | 154.8967405 | -0.18519784 |
| homeostatic | 9dpa | 13.52995049 | 67.79143281 | 40.66069165 | 2.322968818 |
| homeostatic | 9dpa | 30.41136146 | 66.40192312 | 48.40664229 | 1.127034646 |
| homeostatic | 9dpa | 41.37551217 | 36.89290232 | 39.13420724 | -0.163625559 |
| homeostatic | 9dpa | 40.51387714 | 48.40061768 | 44.45724741 | 0.256215962 |
| homeostatic | 9dpa | 517.7597807 | 554.9002048 | 536.3299927 | 0.101415092 |
| homeostatic | 9dpa | 66.08676141 | 29.96166651 | 48.02421396 | -1.136794033 |
| homeostatic | 9dpa | 85.01048797 | 119.7250403 | 102.3677641 | 0.49604146 |
| homeostatic | 9dpa | 76.02707673 | 42.4506065 | 59.23884161 | -0.839585558 |
| homeostatic | 9dpa | 42.14757891 | 34.54344129 | 38.3455101 | -0.298567247 |
| homeostatic | 9dpa | 49.82345208 | 39.86303344 | 44.84324276 | -0.327226737 |
| homeostatic | 9dpa | 166.7145021 | 149.3191142 | 158.0168081 | -0.161492111 |
| homeostatic | 9dpa | 45.20453384 | 64.92764737 | 55.06609061 | 0.518276141 |
| homeostatic | 9dpa | 100.6103624 | 115.1328806 | 107.8716215 | 0.195863385 |
| homeostatic | 9dpa | 357.7168458 | 413.9431964 | 385.8300211 | 0.210320257 |
| homeostatic | 9dpa | 29.43891577 | 55.7392218 | 42.58906879 | 0.922706526 |
| homeostatic | 9dpa | 131.6213299 | 94.85092654 | 113.2361282 | -0.472622396 |
| homeostatic | 9dpa | 43.60972122 | 80.88488353 | 62.24730238 | 0.888474943 |
| homeostatic | 9dpa | 31.24483825 | 40.43406922 | 35.83945374 | 0.3792047 |
| homeostatic | 9dpa | 37.84819243 | 48.6197592 | 43.23397581 | 0.352935169 |
| homeostatic | 9dpa | 34.08993053 | 12.51189036 | 23.30091044 | -1.442741535 |
| homeostatic | 9dpa | 17.14398544 | 48.64888264 | 32.89643404 | 1.505323266 |
| homeostatic | 9dpa | 86.42791936 | 121.3403716 | 103.8841455 | 0.487028575 |
| homeostatic | 9dpa | 28.29005927 | 32.98010547 | 30.63508237 | 0.231569463 |
| homeostatic | 9dpa | 32.92960653 | 14.94711437 | 23.93836045 | -1.133593943 |
| homeostatic | 9dpa | 32.92960653 | 14.94711437 | 23.93836045 | -1.133593943 |
| homeostatic | 9dpa | 32.92960653 | 14.94711437 | 23.93836045 | -1.133593943 |
| homeostatic | 9dpa | 32.92960653 | 14.94711437 | 23.93836045 | -1.133593943 |
| homeostatic | 9dpa | 59.2526139 | 43.58064416 | 51.41662903 | -0.449164853 |
| homeostatic | 9dpa | 71.02398699 | 80.96120308 | 75.99259503 | 0.183964153 |
| homeostatic | 9dpa | 207.4094526 | 219.6411448 | 213.5252987 | 0.090812788 |
| homeostatic | 9dpa | 410.7474515 | 370.8385658 | 390.7930087 | -0.148914334 |

| | | | | | |
|---|---|---|---|---|---|
| homeostatic | 9dpa | 54.82718876 | 15.19395983 | 35.0105743 | -1.846864107 |
| homeostatic | 9dpa | 415.1974088 | 444.5586889 | 429.8780489 | 0.098278762 |
| homeostatic | 9dpa | 36.06182339 | 26.22850495 | 31.14516417 | -0.446120805 |
| homeostatic | 9dpa | 237.5845041 | 255.818818 | 246.701661 | 0.106374992 |
| homeostatic | 9dpa | 47.41345082 | 27.58321671 | 37.49833376 | -0.777142881 |
| homeostatic | 9dpa | 1821.717355 | 1962.346988 | 1892.032172 | 0.107917817 |
| homeostatic | 9dpa | 24.9841526 | 30.08157417 | 27.53286339 | 0.272019352 |
| homeostatic | 9dpa | 273.7815698 | 230.4489495 | 252.1152597 | -0.250309946 |
| homeostatic | 9dpa | 102.1980141 | 121.0822766 | 111.6401453 | 0.239048392 |
| homeostatic | 9dpa | 19.08747887 | 33.74516209 | 26.41632048 | 0.826030887 |
| homeostatic | 9dpa | 19.38800071 | 72.8209609 | 46.1044808 | 1.908963285 |
| homeostatic | 9dpa | 171.4654595 | 201.2752114 | 186.3703354 | 0.234353046 |
| homeostatic | 9dpa | 36.07917281 | 20.88236554 | 28.48076918 | -0.780788276 |
| homeostatic | 9dpa | 118.832393 | 65.46860523 | 92.15049914 | -0.862152598 |
| homeostatic | 9dpa | 69.82706599 | 86.765467 | 78.29626649 | 0.314443034 |
| homeostatic | 9dpa | 23.51431759 | 13.59898849 | 18.55665304 | -0.787062933 |
| homeostatic | 9dpa | 9.181052269 | 33.64231366 | 21.41168296 | 1.874558233 |
| homeostatic | 9dpa | 59.53341234 | 49.95647363 | 54.74494299 | -0.252697439 |
| homeostatic | 9dpa | 17.4104665 | 31.93670729 | 24.6735869 | 0.879314583 |
| homeostatic | 9dpa | 1846.703486 | 1929.073153 | 1887.888319 | 0.063592558 |
| homeostatic | 9dpa | 5363.451279 | 5803.271116 | 5583.361197 | 0.113477992 |
| homeostatic | 9dpa | 11098.10108 | 10324.62212 | 10711.3616 | -0.104080202 |
| homeostatic | 9dpa | 62.43848966 | 39.11141186 | 50.77495076 | -0.672809191 |
| homeostatic | 9dpa | 35.1040037 | 45.1382243 | 40.121114 | 0.363548083 |
| homeostatic | 9dpa | 160.9554929 | 137.9732684 | 149.4643806 | -0.224259305 |
| homeostatic | 9dpa | 43.89708807 | 25.65960074 | 34.7783444 | -0.775693314 |
| homeostatic | 9dpa | 10.81603875 | 39.39472531 | 25.10538203 | 1.865602551 |
| homeostatic | 9dpa | 340.8626484 | 359.361995 | 350.1123217 | 0.081654865 |
| homeostatic | 9dpa | 111.7484623 | 50.43239276 | 81.09042752 | -1.147524375 |
| homeostatic | 9dpa | 23.05726862 | 32.91423826 | 27.98575344 | 0.506504909 |
| homeostatic | 9dpa | 62.47245885 | 56.29050955 | 59.3814842 | -0.148458343 |
| homeostatic | 9dpa | 379.2158751 | 455.603004 | 417.4094395 | 0.264716441 |
| homeostatic | 9dpa | 27.17850358 | 74.32196345 | 50.75023351 | 1.450256409 |
| homeostatic | 9dpa | 50.92450644 | 62.71437049 | 56.81943847 | 0.298690478 |
| homeostatic | 9dpa | 70.82300249 | 77.26545225 | 74.04422737 | 0.120705812 |
| homeostatic | 9dpa | 425.4236395 | 387.0138303 | 406.2187349 | -0.133296953 |
| homeostatic | 9dpa | 871.0871989 | 927.6997061 | 899.3934525 | 0.090402424 |
| homeostatic | 9dpa | 23.60484885 | 4.724828978 | 14.16483892 | -2.320553732 |
| homeostatic | 9dpa | 63.52894221 | 74.44532306 | 68.98713264 | 0.225459726 |
| homeostatic | 9dpa | 55.36023721 | 39.15699916 | 47.25861818 | -0.505220438 |
| homeostatic | 9dpa | 58.2730781 | 50.17978651 | 54.2264323 | -0.203306561 |
| homeostatic | 9dpa | 317.2005693 | 334.0438038 | 325.6221865 | 0.081697233 |
| homeostatic | 9dpa | 64.98146365 | 118.6876961 | 91.83457986 | 0.868393056 |
| homeostatic | 9dpa | 12964.60601 | 13603.40112 | 13284.00357 | 0.069364681 |
| homeostatic | 9dpa | 820.3701811 | 875.9014717 | 848.1358264 | 0.095138461 |

| | | | | | |
|---|---|---|---|---|---|
| homeostatic | 9dpa | 44.69185056 | 27.18359736 | 35.93772396 | -0.711391383 |
| homeostatic | 9dpa | 4.729632987 | 23.60381878 | 14.16672588 | 2.320205784 |
| homeostatic | 9dpa | 38.35191496 | 18.11679097 | 28.23435297 | -1.079474691 |
| homeostatic | 9dpa | 52.89150624 | 31.86706789 | 42.37928706 | -0.729407254 |
| homeostatic | 9dpa | 67.56131583 | 113.9917924 | 90.77655413 | 0.754565318 |
| homeostatic | 9dpa | 106.8977482 | 95.15315301 | 101.0254506 | -0.155204337 |
| homeostatic | 9dpa | 31.79866804 | 25.16699219 | 28.48283012 | -0.32336569 |
| homeostatic | 9dpa | 62.07867412 | 69.56600648 | 65.8223403 | 0.164199985 |
| homeostatic | 9dpa | 2212.822104 | 2573.897042 | 2393.359573 | 0.217848607 |
| homeostatic | 9dpa | 44.46873502 | 99.49544276 | 71.98208889 | 1.162877949 |
| homeostatic | 9dpa | 44.74803775 | 52.08319904 | 48.41561839 | 0.231784657 |
| homeostatic | 9dpa | 37.88302591 | 25.64619335 | 31.76460963 | -0.56330768 |
| homeostatic | 9dpa | 6447.168366 | 5897.714774 | 6172.44157 | -0.128828284 |
| homeostatic | 9dpa | 35.48540077 | 9.618262583 | 22.55183168 | -1.884791694 |
| homeostatic | 9dpa | 77.55928282 | 61.66268755 | 69.61098519 | -0.320945966 |
| homeostatic | 9dpa | 247.9181016 | 216.1675327 | 232.0428172 | -0.199930856 |
| homeostatic | 9dpa | 4420.939446 | 4228.527597 | 4324.733521 | -0.064528245 |
| homeostatic | 9dpa | 74.19146734 | 84.50986513 | 79.35066623 | 0.179012113 |
| homeostatic | 9dpa | 909.7702793 | 844.6508053 | 877.2105423 | -0.106397026 |
| homeostatic | 9dpa | 65.82438012 | 86.91378729 | 76.3690837 | 0.402974086 |
| homeostatic | 9dpa | 168.3145076 | 152.6847453 | 160.4996265 | -0.14629527 |
| homeostatic | 9dpa | 120.3348011 | 42.16374909 | 81.24927511 | -1.513095221 |
| homeostatic | 9dpa | 238.1334385 | 94.74571111 | 166.4395748 | -1.329726123 |
| homeostatic | 9dpa | 164.0887861 | 73.49942216 | 118.7941041 | -1.159558013 |
| homeostatic | 9dpa | 56.74121499 | 39.22864223 | 47.98492861 | -0.543561848 |
| homeostatic | 9dpa | 67.96386536 | 59.14918041 | 63.55652288 | -0.195873275 |
| homeostatic | 9dpa | 21.64966507 | 46.03597965 | 33.84282236 | 1.091268643 |
| homeostatic | 9dpa | 7315.498552 | 8629.566734 | 7972.532643 | 0.238292329 |
| homeostatic | 9dpa | 49.03829686 | 38.61973101 | 43.82901394 | -0.357041244 |
| homeostatic | 9dpa | 80.45603663 | 67.4836972 | 73.96986691 | -0.246957924 |
| homeostatic | 9dpa | 300.173504 | 243.946905 | 272.0602045 | -0.299401642 |
| homeostatic | 9dpa | 40.82208861 | 30.94309684 | 35.88259272 | -0.406571028 |
| homeostatic | 9dpa | 244.3220875 | 272.7561391 | 258.5391133 | 0.16184197 |
| homeostatic | 9dpa | 80.74826246 | 109.6065954 | 95.17742893 | 0.440790584 |
| homeostatic | 9dpa | 44.40953127 | 34.11658593 | 39.2630586 | -0.377193783 |
| homeostatic | 9dpa | 55.96176605 | 31.35203495 | 43.6569005 | -0.833437401 |
| homeostatic | 9dpa | 991.8121034 | 1038.71823 | 1015.265167 | 0.065440677 |
| homeostatic | 9dpa | 102.9090719 | 47.30214598 | 75.10560892 | -1.119639301 |
| homeostatic | 9dpa | 447.848186 | 495.1459157 | 471.4970509 | 0.14266054 |
| homeostatic | 9dpa | 111.5640856 | 157.1344089 | 134.3492473 | 0.49738372 |
| homeostatic | 9dpa | 54.89654053 | 34.63531386 | 44.76592719 | -0.665777778 |
| homeostatic | 9dpa | 13.31908272 | 28.64504943 | 20.98206608 | 1.106608302 |
| homeostatic | 9dpa | 283.141048 | 264.8062562 | 273.9736521 | -0.096357726 |
| homeostatic | 9dpa | 11836.719 | 11231.28965 | 11534.00433 | -0.075761986 |
| homeostatic | 9dpa | 148.2381603 | 168.8886255 | 158.5633929 | 0.185466823 |

| | | | | | |
|---|---|---|---|---|---|
| homeostatic | 9dpa | 85.67948156 | 72.77238953 | 79.22593555 | -0.239380257 |
| homeostatic | 9dpa | 29.40408188 | 7.840807456 | 18.62244467 | -1.907244398 |
| homeostatic | 9dpa | 85.22341281 | 64.67383706 | 74.94862494 | -0.396663473 |
| homeostatic | 9dpa | 98.72159825 | 83.92031967 | 91.32095896 | -0.232307548 |
| homeostatic | 9dpa | 14253.92684 | 15440.64187 | 14847.28435 | 0.11542288 |
| homeostatic | 9dpa | 267.8119255 | 308.659355 | 288.2356402 | 0.205497663 |
| homeostatic | 9dpa | 50.37473586 | 41.33797717 | 45.85635652 | -0.281274336 |
| homeostatic | 9dpa | 213.221039 | 267.6098186 | 240.4154288 | 0.327216021 |
| homeostatic | 9dpa | 154.9414546 | 87.0600398 | 121.0007472 | -0.831109114 |
| homeostatic | 9dpa | 49.29054069 | 58.63620462 | 53.96337265 | 0.25135521 |
| homeostatic | 9dpa | 82.70670153 | 22.68311038 | 52.69490595 | -1.867204577 |
| homeostatic | 9dpa | 41.11127968 | 19.58132096 | 30.34630032 | -1.063530762 |
| homeostatic | 9dpa | 76.66101117 | 34.35977116 | 55.51039117 | -1.156683357 |
| homeostatic | 9dpa | 89.43011642 | 80.22032984 | 84.82522313 | -0.153897696 |
| homeostatic | 9dpa | 99.72621685 | 36.19964391 | 67.96293038 | -1.460641658 |
| homeostatic | 9dpa | 120.7339166 | 142.7711772 | 131.7525469 | 0.235915396 |
| homeostatic | 9dpa | 290.3647425 | 259.710869 | 275.0378057 | -0.165424837 |
| homeostatic | 9dpa | 59.74550019 | 25.91499926 | 42.83024973 | -1.203163532 |
| homeostatic | 9dpa | 432.2486707 | 334.567422 | 383.4080464 | -0.368462413 |
| homeostatic | 9dpa | 93.56625394 | 106.8087698 | 100.1875119 | 0.19661964 |
| homeostatic | 9dpa | 33791.05983 | 31169.45236 | 32480.25609 | -0.116450974 |
| homeostatic | 9dpa | 24.15766268 | 4.842031154 | 14.49984692 | -2.309947973 |
| homeostatic | 9dpa | 597.4831835 | 634.0977649 | 615.7904742 | 0.086115989 |
| homeostatic | 9dpa | 188.2722234 | 169.0694853 | 178.6708543 | -0.151392482 |
| homeostatic | 9dpa | 121.9380009 | 158.193996 | 140.0659985 | 0.376341586 |
| homeostatic | 9dpa | 37.88937767 | 31.61662367 | 34.75300067 | -0.260832753 |
| homeostatic | 9dpa | 51.0298333 | 62.52088266 | 56.77535798 | 0.280547398 |
| homeostatic | 9dpa | 102.1921488 | 77.28179782 | 89.73697331 | -0.402663819 |
| homeostatic | 9dpa | 88.45891807 | 60.08612499 | 74.27252153 | -0.558202802 |
| homeostatic | 9dpa | 13.98669191 | 29.40022475 | 21.69345833 | 1.07384102 |
| homeostatic | 9dpa | 36.7785241 | 32.85402175 | 34.81627293 | -0.176237298 |
| homeostatic | 9dpa | 39.21022376 | 45.97330508 | 42.59176442 | 0.239077971 |
| homeostatic | 9dpa | 119.2997244 | 91.79097139 | 105.5453479 | -0.372722699 |
| homeostatic | 9dpa | 165.6079327 | 208.8822579 | 187.2450953 | 0.333630296 |
| homeostatic | 9dpa | 40.0217247 | 8.121888547 | 24.07180662 | -2.30215109 |
| homeostatic | 9dpa | 42.12906275 | 8.515296168 | 25.32217946 | -2.301730227 |
| homeostatic | 9dpa | 49.81936597 | 69.20039194 | 59.50987896 | 0.469862732 |
| homeostatic | 9dpa | 866.5271487 | 930.1238819 | 898.3255153 | 0.10278189 |
| homeostatic | 9dpa | 787.2486565 | 735.0787732 | 761.1637148 | -0.100493037 |
| homeostatic | 9dpa | 35.43814872 | 13.2081736 | 24.32316116 | -1.420224945 |
| homeostatic | 9dpa | 61.47558998 | 67.91355564 | 64.69457281 | 0.1500292 |
| homeostatic | 9dpa | 400.7969936 | 459.4497989 | 430.1233962 | 0.195031096 |
| homeostatic | 9dpa | 53.65419625 | 14.89381529 | 34.27400577 | -1.846573043 |
| homeostatic | 9dpa | 63.49938417 | 17.71810867 | 40.60874642 | -1.841379983 |
| homeostatic | 9dpa | 63.49938417 | 17.71810867 | 40.60874642 | -1.841379983 |

| | | | | | |
|---|---|---|---|---|---|
| homeostatic | 9dpa | 63.49938417 | 17.71810867 | 40.60874642 | -1.841379983 |
| homeostatic | 9dpa | 29.5570786 | 10.8197321 | 20.18840535 | -1.445009869 |
| homeostatic | 9dpa | 26.70851569 | 97.56907159 | 62.13879364 | 1.869262073 |
| homeostatic | 9dpa | 30.04413847 | 6.09141641 | 18.06777744 | -2.303401615 |
| homeostatic | 9dpa | 606.1239154 | 662.1147818 | 634.1193486 | 0.127236297 |
| homeostatic | 9dpa | 56.76901532 | 103.0786353 | 79.92382532 | 0.859785383 |
| homeostatic | 9dpa | 8.874698462 | 32.33178421 | 20.60324134 | 1.866009689 |
| homeostatic | 9dpa | 326.7356714 | 374.435567 | 350.5856192 | 0.196796285 |
| homeostatic | 9dpa | 1257.889727 | 1187.068908 | 1222.479318 | -0.083581459 |
| homeostatic | 9dpa | 93.53828039 | 70.74377779 | 82.14102909 | -0.400316151 |
| homeostatic | 9dpa | 331.0986383 | 354.5823662 | 342.8405023 | 0.101696043 |
| homeostatic | 9dpa | 346.259304 | 372.7737835 | 359.5165438 | 0.10660805 |
| homeostatic | 9dpa | 182.9349108 | 205.5164673 | 194.2256891 | 0.164337167 |
| homeostatic | 9dpa | 50.35647992 | 39.30590418 | 44.83119205 | -0.364091857 |
| homeostatic | 9dpa | 295.5229461 | 230.3994143 | 262.9611802 | -0.358739396 |
| homeostatic | 9dpa | 65.33637058 | 74.67214966 | 70.00426012 | 0.200017667 |
| homeostatic | 9dpa | 248.3562489 | 211.0563635 | 229.7063062 | -0.232487412 |
| homeostatic | 9dpa | 151.3700668 | 130.0763893 | 140.7232281 | -0.223128979 |
| homeostatic | 9dpa | 58.96922266 | 46.8970402 | 52.93313143 | -0.336043206 |
| homeostatic | 9dpa | 472.9059451 | 424.7643242 | 448.8351347 | -0.154019141 |
| homeostatic | 9dpa | 330.1789836 | 235.7956183 | 282.987301 | -0.485771033 |
| homeostatic | 9dpa | 303.2831157 | 242.9867525 | 273.1349341 | -0.319252485 |
| homeostatic | 9dpa | 62.37102287 | 53.21472731 | 57.79287509 | -0.226408437 |
| homeostatic | 9dpa | 217.2887166 | 141.9663655 | 179.6275411 | -0.614163422 |
| homeostatic | 9dpa | 2422.271691 | 2299.228638 | 2360.750164 | -0.075033964 |
| homeostatic | 9dpa | 24.13744463 | 65.14735868 | 44.64240165 | 1.433448421 |
| homeostatic | 9dpa | 13.80805911 | 38.33711325 | 26.07258618 | 1.475304853 |
| homeostatic | 9dpa | 56.99005381 | 43.94316409 | 50.46660895 | -0.380083114 |
| homeostatic | 9dpa | 35.30867726 | 20.80108146 | 28.05487936 | -0.767662093 |
| homeostatic | 9dpa | 73.65456045 | 65.92310987 | 69.78883516 | -0.15074633 |
| homeostatic | 9dpa | 23.68538593 | 16.59158236 | 20.13848415 | -0.515532179 |
| homeostatic | 9dpa | 24.47660948 | 6.614760569 | 15.54568503 | -1.887287467 |
| homeostatic | 9dpa | 34.00599522 | 24.92907452 | 29.46753487 | -0.456005123 |
| homeostatic | 9dpa | 20.94321617 | 31.40832834 | 26.17577225 | 0.582034911 |
| homeostatic | 9dpa | 72.19928814 | 59.9670733 | 66.08318072 | -0.273321686 |
| homeostatic | 9dpa | 8.874698462 | 31.88563087 | 20.38016467 | 1.846970074 |
| homeostatic | 9dpa | 40.79610583 | 75.66919309 | 58.23264946 | 0.890511772 |
| homeostatic | 9dpa | 45.19886294 | 58.60510563 | 51.90198429 | 0.369550976 |
| homeostatic | 9dpa | 242.190031 | 263.087329 | 252.63868 | 0.121302661 |
| homeostatic | 9dpa | 163.0373236 | 181.1238828 | 172.0806032 | 0.150762608 |
| homeostatic | 9dpa | 11.95145627 | 58.55642708 | 35.25394167 | 2.290931173 |
| homeostatic | 9dpa | 269.3384908 | 238.9011528 | 254.1198218 | -0.174077415 |
| homeostatic | 9dpa | 960.3247408 | 1033.286921 | 996.805831 | 0.106078432 |
| homeostatic | 9dpa | 792.1445341 | 819.9648771 | 806.0547056 | 0.051816106 |
| homeostatic | 9dpa | 1281.354296 | 1167.20312 | 1224.278708 | -0.134078664 |

| | | | | | |
|---|---|---|---|---|---|
| homeostatic | 9dpa | 93.97433372 | 69.92400239 | 81.94916805 | -0.425789312 |
| homeostatic | 9dpa | 25.37317384 | 20.81192029 | 23.09254706 | -0.293510727 |
| homeostatic | 9dpa | 44.24160749 | 37.94170267 | 41.09165508 | -0.225310294 |
| homeostatic | 9dpa | 13.72933749 | 37.51872195 | 25.62402972 | 1.45059919 |
| homeostatic | 9dpa | 132.8102674 | 79.7217195 | 106.2659935 | -0.735173612 |
| homeostatic | 9dpa | 78.59420213 | 141.8536763 | 110.2239392 | 0.850866424 |
| homeostatic | 9dpa | 32.74712295 | 25.06156119 | 28.90434207 | -0.402782296 |
| homeostatic | 9dpa | 176.9544299 | 152.2559683 | 164.6051991 | -0.221006609 |
| homeostatic | 9dpa | 8.79446782 | 43.1348176 | 25.96464271 | 2.291214201 |
| homeostatic | 9dpa | 256.450005 | 281.4478524 | 268.9489287 | 0.130803864 |
| homeostatic | 9dpa | 22.39203976 | 30.88698578 | 26.63951277 | 0.453705581 |
| homeostatic | 9dpa | 31.03475731 | 26.17451459 | 28.60463595 | -0.218462539 |
| homeostatic | 9dpa | 953.7944871 | 920.4803569 | 937.137422 | -0.049016462 |
| homeostatic | 9dpa | 57.35203161 | 69.74426473 | 63.54814817 | 0.270225421 |
| homeostatic | 9dpa | 28.0849252 | 32.18919864 | 30.13706192 | 0.207191831 |
| homeostatic | 9dpa | 210.7006288 | 144.8879277 | 177.7942782 | -0.539825441 |
| homeostatic | 9dpa | 15.53654244 | 28.20773986 | 21.87214115 | 0.85932208 |
| homeostatic | 9dpa | 33.29931954 | 12.25126165 | 22.7752906 | -1.442664323 |
| homeostatic | 9dpa | 90.58781822 | 111.5411034 | 101.0644608 | 0.298947725 |
| homeostatic | 9dpa | 15.53072231 | 54.84276529 | 35.1867438 | 1.821677083 |
| homeostatic | 9dpa | 100.5509082 | 27.71645419 | 64.13368121 | -1.856750696 |
| homeostatic | 9dpa | 264.9808261 | 316.0327388 | 290.5067825 | 0.252685819 |
| homeostatic | 9dpa | 28.32707151 | 37.77655052 | 33.05181101 | 0.404655605 |
| homeostatic | 9dpa | 191.3104967 | 175.1059223 | 183.2082095 | -0.121909206 |
| homeostatic | 9dpa | 62.16810371 | 138.7751846 | 100.4716442 | 1.158254327 |
| homeostatic | 9dpa | 212.2916694 | 155.6764319 | 183.9840506 | -0.446980649 |
| homeostatic | 9dpa | 38.0802364 | 23.51461278 | 30.79742459 | -0.689766832 |
| homeostatic | 9dpa | 85.89226846 | 78.41103295 | 82.1516507 | -0.133384508 |
| homeostatic | 9dpa | 7.666971945 | 20.90542214 | 14.28619704 | 1.440264852 |
| homeostatic | 9dpa | 25.82082711 | 69.88313171 | 47.85197941 | 1.435894166 |
| homeostatic | 9dpa | 98.16935238 | 113.7817847 | 105.9755686 | 0.211845617 |
| homeostatic | 9dpa | 371.936652 | 329.689931 | 350.8132915 | -0.176378904 |
| homeostatic | 9dpa | 393.1771989 | 415.221796 | 404.1994974 | 0.078197283 |
| homeostatic | 9dpa | 31.26270552 | 22.02821684 | 26.64546118 | -0.487353182 |
| homeostatic | 9dpa | 1190.942404 | 1137.816178 | 1164.379291 | -0.064819298 |
| homeostatic | 9dpa | 2441.376907 | 2600.18551 | 2520.781208 | 0.091095525 |
| homeostatic | 9dpa | 104.1151262 | 95.1403839 | 99.62775503 | -0.125871802 |
| homeostatic | 9dpa | 56.85694202 | 66.27857134 | 61.56775668 | 0.231008398 |
| homeostatic | 9dpa | 103.4536278 | 76.05952037 | 89.7565741 | -0.443726748 |
| homeostatic | 9dpa | 46.89062563 | 102.2340418 | 74.56233371 | 1.124040437 |
| homeostatic | 9dpa | 183.8929818 | 166.4089938 | 175.1509878 | -0.144028148 |
| homeostatic | 9dpa | 7.210692501 | 35.21057989 | 21.2106362 | 2.289446836 |
| homeostatic | 9dpa | 22.10414855 | 31.48940279 | 26.79677567 | 0.519115154 |
| homeostatic | 9dpa | 35.94410181 | 75.35334181 | 55.64872181 | 1.067293044 |
| homeostatic | 9dpa | 113.7136946 | 89.08866949 | 101.401182 | -0.355810001 |

| | | | | | |
|---|---|---|---|---|---|
| homeostatic | 9dpa | 39.42824254 | 35.05726523 | 37.24275388 | -0.187459287 |
| homeostatic | 9dpa | 14.18889896 | 69.06094589 | 41.62492243 | 2.28391437 |
| homeostatic | 9dpa | 1195.16157 | 1277.416031 | 1236.288801 | 0.095099698 |
| homeostatic | 9dpa | 315.9187634 | 333.5061229 | 324.7124431 | 0.07795 |
| homeostatic | 9dpa | 627.1138198 | 533.0174699 | 580.0656448 | -0.233429695 |
| homeostatic | 9dpa | 4642.16761 | 3940.26923 | 4291.21842 | -0.236686134 |
| homeostatic | 9dpa | 42.61035629 | 30.79865552 | 36.7045059 | -0.453341423 |
| homeostatic | 9dpa | 35.44582876 | 13.32184111 | 24.38383493 | -1.407394398 |
| homeostatic | 9dpa | 4103.557848 | 3942.378185 | 4022.968017 | -0.057737661 |
| homeostatic | 9dpa | 105.8573824 | 78.59800551 | 92.22769394 | -0.431101265 |
| homeostatic | 9dpa | 89.8633749 | 75.04789481 | 82.45563486 | -0.256660385 |
| homeostatic | 9dpa | 343.5675337 | 323.6714945 | 333.6195141 | -0.077832321 |
| homeostatic | 9dpa | 15.62168605 | 42.21555781 | 28.91862193 | 1.435169784 |
| homeostatic | 9dpa | 368.8736979 | 422.2481729 | 395.5609354 | 0.196406788 |
| homeostatic | 9dpa | 52.28470065 | 68.9839027 | 60.63430168 | 0.396794005 |
| homeostatic | 9dpa | 52.28470065 | 68.9839027 | 60.63430168 | 0.396794005 |
| homeostatic | 9dpa | 32.4760679 | 27.17870148 | 29.82738469 | -0.271004591 |
| homeostatic | 9dpa | 94.67405861 | 134.5226735 | 114.598366 | 0.505701558 |
| homeostatic | 9dpa | 138.0751239 | 173.415319 | 155.7452214 | 0.326943962 |
| homeostatic | 9dpa | 133.1682531 | 153.6974019 | 143.4328275 | 0.208217488 |
| homeostatic | 9dpa | 670.8010731 | 613.6887984 | 642.2449358 | -0.129234512 |
| homeostatic | 9dpa | 36.17781217 | 54.81258447 | 45.49519832 | 0.599097114 |
| homeostatic | 9dpa | 38.23678013 | 30.09201185 | 34.16439599 | -0.343460962 |
| homeostatic | 9dpa | 21.38144013 | 77.79923129 | 49.59033571 | 1.86311922 |
| homeostatic | 9dpa | 59.15257219 | 12.18283282 | 35.6677025 | -2.280272819 |
| homeostatic | 9dpa | 18.16200577 | 33.06946692 | 25.61573635 | 0.860136423 |
| homeostatic | 9dpa | 441.254739 | 387.6511871 | 414.452963 | -0.187903302 |
| homeostatic | 9dpa | 298.6653459 | 276.8455719 | 287.7554589 | -0.107038238 |
| homeostatic | 9dpa | 32.20973961 | 88.35422336 | 60.28198149 | 1.456703454 |
| homeostatic | 9dpa | 1149.134855 | 1332.385422 | 1240.760139 | 0.213388323 |
| homeostatic | 9dpa | 582.8894654 | 673.8942882 | 628.3918768 | 0.210064456 |
| homeostatic | 9dpa | 56.73377027 | 20.78067815 | 38.75722421 | -1.453606657 |
| homeostatic | 9dpa | 78.2336653 | 28.39690119 | 53.31528324 | -1.461175672 |
| homeostatic | 9dpa | 115.0656202 | 81.38968083 | 98.22765053 | -0.498818328 |
| homeostatic | 9dpa | 154.0350875 | 139.6076283 | 146.8213579 | -0.133654986 |
| homeostatic | 9dpa | 231.4613282 | 260.9522469 | 246.2067875 | 0.167352653 |
| homeostatic | 9dpa | 12.51900239 | 33.39780216 | 22.95840228 | 1.414662556 |
| homeostatic | 9dpa | 14.69871933 | 52.15842828 | 33.4285738 | 1.827956282 |
| homeostatic | 9dpa | 17.04450391 | 35.59299954 | 26.31875172 | 1.060942955 |
| homeostatic | 9dpa | 74.70039197 | 44.97635699 | 59.83837448 | -0.730110413 |
| homeostatic | 9dpa | 194.582919 | 131.3563008 | 162.9696099 | -0.565700656 |
| homeostatic | 9dpa | 29.72908124 | 47.4574093 | 38.59324527 | 0.671779956 |
| homeostatic | 9dpa | 197.9614672 | 224.2400736 | 211.1007704 | 0.179023476 |
| homeostatic | 9dpa | 45.48415218 | 21.99021484 | 33.73718351 | -1.046481719 |
| homeostatic | 9dpa | 45.48415218 | 21.99021484 | 33.73718351 | -1.046481719 |

| | | | | | |
|---|---|---|---|---|---|
| homeostatic | 9dpa | 252.7863221 | 313.5244335 | 283.1553778 | 0.309596306 |
| homeostatic | 9dpa | 44.21907546 | 39.4831663 | 41.85112088 | -0.154853381 |
| homeostatic | 9dpa | 109.4916872 | 116.7471906 | 113.1194389 | 0.094111139 |
| homeostatic | 9dpa | 158.1178373 | 187.5313775 | 172.8246074 | 0.245839002 |
| homeostatic | 9dpa | 1936.039558 | 1852.119306 | 1894.079432 | -0.063293271 |
| homeostatic | 9dpa | 15.88151729 | 42.41854362 | 29.15003046 | 1.417668077 |
| homeostatic | 9dpa | 256.3741907 | 229.5843438 | 242.9792673 | -0.155618427 |
| homeostatic | 9dpa | 23.18772802 | 15.29871144 | 19.24321973 | -0.588551211 |
| homeostatic | 9dpa | 41.07360253 | 36.22395863 | 38.64878058 | -0.189660155 |
| homeostatic | 9dpa | 82.26557763 | 30.27962392 | 56.27260077 | -1.439399539 |
| homeostatic | 9dpa | 148.3443876 | 165.9842679 | 157.1643278 | 0.156915115 |
| homeostatic | 9dpa | 13.29410448 | 27.97569665 | 20.63490056 | 1.074030954 |
| homeostatic | 9dpa | 66.08989532 | 48.36710387 | 57.2284996 | -0.445198756 |
| homeostatic | 9dpa | 80.39495267 | 35.98375971 | 58.18935619 | -1.161915545 |
| homeostatic | 9dpa | 12283.77792 | 10991.53302 | 11637.65547 | -0.160408138 |
| homeostatic | 9dpa | 50.18520518 | 89.67188806 | 69.92854662 | 0.839760784 |
| homeostatic | 9dpa | 35.4578345 | 44.4571353 | 39.9574849 | 0.322447244 |
| homeostatic | 9dpa | 19.51368985 | 35.00794346 | 27.26081665 | 0.841443107 |
| homeostatic | 9dpa | 530.9793612 | 492.3075575 | 511.6434594 | -0.10915805 |
| homeostatic | 9dpa | 81.85094923 | 65.78103242 | 73.81599083 | -0.313110862 |
| homeostatic | 9dpa | 70.92961648 | 83.31725944 | 77.12343796 | 0.238925143 |
| homeostatic | 9dpa | 41.11556012 | 73.01618284 | 57.06587148 | 0.827418412 |
| homeostatic | 9dpa | 25.30937145 | 47.89655273 | 36.60296209 | 0.920944518 |
| homeostatic | 9dpa | 88.76477093 | 24.87328367 | 56.8190273 | -1.835861657 |
| homeostatic | 9dpa | 99.47853024 | 84.4501338 | 91.96433202 | -0.2325733 |
| homeostatic | 9dpa | 69.75521131 | 85.25395773 | 77.50458452 | 0.287014184 |
| homeostatic | 9dpa | 12.66774834 | 33.95526893 | 23.31150864 | 1.421661282 |
| homeostatic | 9dpa | 16.36936851 | 58.44763956 | 37.40850404 | 1.836085444 |
| homeostatic | 9dpa | 37.29949798 | 20.82045328 | 29.05997563 | -0.836998444 |
| homeostatic | 9dpa | 34.86843279 | 57.53196102 | 46.2001969 | 0.723658154 |
| homeostatic | 9dpa | 241.5640331 | 308.7685674 | 275.1663003 | 0.354342899 |
| homeostatic | 9dpa | 246.8817189 | 261.8268026 | 254.3542608 | 0.08215989 |
| homeostatic | 9dpa | 67.66472473 | 147.4921534 | 107.5784391 | 1.123975576 |
| homeostatic | 9dpa | 26.63619527 | 31.17885381 | 28.90752454 | 0.226399531 |
| homeostatic | 9dpa | 35.08046819 | 23.65422028 | 29.36734424 | -0.566891664 |
| homeostatic | 9dpa | 156.2271196 | 135.1786446 | 145.7028821 | -0.206203395 |
| homeostatic | 9dpa | 83.07929342 | 101.7190801 | 92.39918676 | 0.288036417 |
| homeostatic | 9dpa | 57.24009456 | 70.61805974 | 63.92907715 | 0.297838547 |
| homeostatic | 9dpa | 216.6380477 | 160.1600516 | 188.3990496 | -0.432674945 |
| homeostatic | 9dpa | 161.1365379 | 149.9403979 | 155.5384679 | -0.108465254 |
| homeostatic | 9dpa | 51.97209576 | 60.62019484 | 56.2961453 | 0.217248373 |
| homeostatic | 9dpa | 89.95311328 | 32.37334377 | 61.16322853 | -1.473843237 |
| homeostatic | 9dpa | 160.3652677 | 124.4066003 | 142.385934 | -0.36570469 |
| homeostatic | 9dpa | 1110.361866 | 1258.820478 | 1184.591172 | 0.180529234 |
| homeostatic | 9dpa | 80.71311906 | 60.77880736 | 70.74596321 | -0.409476894 |

| | | | | | |
|---|---|---|---|---|---|
| homeostatic | 9dpa | 18.58139991 | 89.45453978 | 54.01796984 | 2.267723427 |
| homeostatic | 9dpa | 192.9900241 | 156.7626567 | 174.8763404 | -0.299805018 |
| homeostatic | 9dpa | 282.3318065 | 217.8036409 | 250.0677237 | -0.374062476 |
| homeostatic | 9dpa | 110.6514161 | 59.804721 | 85.22806857 | -0.887199153 |
| homeostatic | 9dpa | 719.4258957 | 780.1898935 | 749.8078946 | 0.116701024 |
| homeostatic | 9dpa | 51.81879097 | 30.18874636 | 41.00376866 | -0.774089678 |
| homeostatic | 9dpa | 52.18004788 | 44.31915889 | 48.24960339 | -0.245214822 |
| homeostatic | 9dpa | 26.37227462 | 15.50828114 | 20.94027788 | -0.758623937 |
| homeostatic | 9dpa | 148.2666633 | 218.1081062 | 183.1873848 | 0.556630707 |
| homeostatic | 9dpa | 114.1135256 | 90.0783387 | 102.0959322 | -0.334964512 |
| homeostatic | 9dpa | 14.52361216 | 33.28007493 | 23.90184355 | 1.193680164 |
| homeostatic | 9dpa | 39.60295014 | 8.181362985 | 23.89215656 | -2.270280913 |
| homeostatic | 9dpa | 581.0061578 | 526.5016004 | 553.7538791 | -0.143675161 |
| homeostatic | 9dpa | 42.40659713 | 23.94130858 | 33.17395285 | -0.822894827 |
| homeostatic | 9dpa | 196.5628886 | 87.37161575 | 141.9672522 | -1.169805346 |
| homeostatic | 9dpa | 140.5474966 | 65.00925595 | 102.7783763 | -1.111753568 |
| homeostatic | 9dpa | 57.27876812 | 68.76971519 | 63.02424165 | 0.267711915 |
| homeostatic | 9dpa | 55.18933454 | 66.20699687 | 60.6981657 | 0.259667397 |
| homeostatic | 9dpa | 180.6673249 | 143.7031444 | 162.1852346 | -0.329425672 |
| homeostatic | 9dpa | 58.21761339 | 41.51630573 | 49.86695956 | -0.489351075 |
| homeostatic | 9dpa | 180.0955648 | 147.1617479 | 163.6286564 | -0.28846751 |
| homeostatic | 9dpa | 79.13256424 | 89.00071621 | 84.06664022 | 0.16650939 |
| homeostatic | 9dpa | 50.72906744 | 10.51889527 | 30.62398135 | -2.265816926 |
| homeostatic | 9dpa | 780.8280304 | 832.8148862 | 806.8214583 | 0.095135438 |
| homeostatic | 9dpa | 163.2921168 | 195.0906481 | 179.1913825 | 0.25231783 |
| homeostatic | 9dpa | 56.61947101 | 39.63205879 | 48.1257649 | -0.519729661 |
| homeostatic | 9dpa | 158.6030553 | 116.3404522 | 137.4717538 | -0.447091637 |
| homeostatic | 9dpa | 78.94240827 | 64.11169553 | 71.5270519 | -0.304342347 |
| homeostatic | 9dpa | 40.30317761 | 8.348329577 | 24.3257536 | -2.266233359 |
| homeostatic | 9dpa | 65.93186666 | 86.2728698 | 76.10236823 | 0.392354791 |
| homeostatic | 9dpa | 687.9242806 | 508.1648417 | 598.0445612 | -0.437091241 |
| homeostatic | 9dpa | 11.04945957 | 38.22732715 | 24.63839336 | 1.788366776 |
| homeostatic | 9dpa | 261.2277232 | 240.6175354 | 250.9226293 | -0.122271331 |
| homeostatic | 9dpa | 13571.34324 | 14993.02258 | 14282.18291 | 0.143660642 |
| homeostatic | 9dpa | 8.624624859 | 31.98564246 | 20.30513366 | 1.892082799 |
| homeostatic | 9dpa | 26.42501541 | 42.52354463 | 34.47428002 | 0.685212219 |
| homeostatic | 9dpa | 550.9385087 | 462.0546694 | 506.4965891 | -0.254988347 |
| homeostatic | 9dpa | 30.49513682 | 84.29964545 | 57.39739114 | 1.466572156 |
| homeostatic | 9dpa | 161.1519057 | 133.4830753 | 147.3174905 | -0.269438384 |
| homeostatic | 9dpa | 26.09923498 | 30.90150867 | 28.50037183 | 0.246225571 |
| homeostatic | 9dpa | 75.60667958 | 83.52804608 | 79.56736283 | 0.136098712 |
| homeostatic | 9dpa | 2129.703266 | 2040.715313 | 2085.209289 | -0.061853403 |
| homeostatic | 9dpa | 59.69840428 | 50.70626119 | 55.20233273 | -0.238104077 |
| homeostatic | 9dpa | 55.55389974 | 46.11415229 | 50.83402601 | -0.263600087 |
| homeostatic | 9dpa | 89.49120739 | 75.7580678 | 82.62463759 | -0.240722535 |

| | | | | | |
|---|---|---|---|---|---|
| homeostatic | 9dpa | 247.2085959 | 261.2893001 | 254.248948 | 0.079051823 |
| homeostatic | 9dpa | 94.98470117 | 85.1728564 | 90.07877878 | -0.167541863 |
| homeostatic | 9dpa | 1337.2056 | 1220.969881 | 1279.087741 | -0.13054591 |
| homeostatic | 9dpa | 47.38735112 | 27.49222158 | 37.43978635 | -0.785921552 |
| homeostatic | 9dpa | 88.27655597 | 145.5227927 | 116.8996743 | 0.722256085 |
| homeostatic | 9dpa | 2404.916307 | 2296.109741 | 2350.513024 | -0.066062763 |
| homeostatic | 9dpa | 8.874698462 | 42.55023559 | 25.71246702 | 2.262314299 |
| homeostatic | 9dpa | 98.55799872 | 116.6038013 | 107.5809 | 0.247902004 |
| homeostatic | 9dpa | 96.2873791 | 122.3717165 | 109.3295478 | 0.343918217 |
| homeostatic | 9dpa | 125.4840659 | 136.4413377 | 130.9627018 | 0.116281495 |
| homeostatic | 9dpa | 37.78105639 | 22.72357609 | 30.25231624 | -0.723813222 |
| homeostatic | 9dpa | 132.1740443 | 141.7469823 | 136.9605133 | 0.090063741 |
| homeostatic | 9dpa | 117.355755 | 54.2750253 | 85.81539016 | -1.111427404 |
| homeostatic | 9dpa | 16.04505361 | 28.87416382 | 22.45960871 | 0.85399223 |
| homeostatic | 9dpa | 565.680275 | 540.4127704 | 553.0465227 | -0.065250637 |
| homeostatic | 9dpa | 40.14442959 | 33.89350616 | 37.01896788 | -0.24498314 |
| homeostatic | 9dpa | 24.68686568 | 11.11932387 | 17.90309478 | -1.147743729 |
| homeostatic | 9dpa | 14.54311932 | 39.88613824 | 27.21462878 | 1.456885323 |
| homeostatic | 9dpa | 2574.391279 | 2404.645907 | 2489.518593 | -0.098278328 |
| homeostatic | 9dpa | 42.79564373 | 20.4818941 | 31.63876892 | -1.059014371 |
| homeostatic | 9dpa | 178.6754372 | 224.7827209 | 201.729079 | 0.334014717 |
| homeostatic | 9dpa | 47.50331394 | 9.922140854 | 28.7127274 | -2.258836947 |
| homeostatic | 9dpa | 88.61858252 | 110.6278843 | 99.6232334 | 0.324050674 |
| homeostatic | 9dpa | 91.33594647 | 69.91524834 | 80.62559741 | -0.391553607 |
| homeostatic | 9dpa | 4607.275884 | 5356.37119 | 4981.823537 | 0.217304058 |
| homeostatic | 9dpa | 349.1914221 | 322.5792136 | 335.8853179 | -0.115902053 |
| homeostatic | 9dpa | 42.70725774 | 11.7884353 | 27.24784652 | -1.855651618 |
| homeostatic | 9dpa | 230.0014961 | 274.3221129 | 252.1618045 | 0.25135699 |
| homeostatic | 9dpa | 155.7666228 | 181.3901188 | 168.5783708 | 0.223512529 |
| homeostatic | 9dpa | 34016.21847 | 37231.95067 | 35624.08457 | 0.130302097 |
| homeostatic | 9dpa | 171.3217214 | 217.6862696 | 194.5039955 | 0.344834633 |
| homeostatic | 9dpa | 50.80654502 | 59.18946507 | 54.99800505 | 0.224376682 |
| homeostatic | 9dpa | 32.91997153 | 6.845630253 | 19.88280089 | -2.259841186 |
| homeostatic | 9dpa | 147.0510709 | 114.4653854 | 130.7582282 | -0.364429726 |
| homeostatic | 9dpa | 16.91196401 | 60.85639835 | 38.88418118 | 1.847237738 |
| homeostatic | 9dpa | 40.30441689 | 67.37943447 | 53.84192568 | 0.740487942 |
| homeostatic | 9dpa | 24.42019358 | 32.63024488 | 28.52521923 | 0.428522745 |
| homeostatic | 9dpa | 39.39472485 | 31.57015869 | 35.48244177 | -0.300467715 |
| homeostatic | 9dpa | 39.78174919 | 54.77902941 | 47.2803893 | 0.457690029 |
| homeostatic | 9dpa | 68.90434853 | 55.9576428 | 62.43099567 | -0.30644419 |
| homeostatic | 9dpa | 62.49569275 | 56.73254032 | 59.61411653 | -0.149628484 |
| homeostatic | 9dpa | 144.8193985 | 155.0267867 | 149.9230926 | 0.091958816 |
| homeostatic | 9dpa | 14.88294554 | 71.0439248 | 42.96343517 | 2.25325259 |
| homeostatic | 9dpa | 43.66612289 | 9.167946242 | 26.41703457 | -2.25570223 |
| homeostatic | 9dpa | 81.32241419 | 91.83668697 | 86.57955058 | 0.164464177 |

| | | | | | |
|---|---|---|---|---|---|
| homeostatic | 9dpa | 53.06148555 | 71.42211878 | 62.24180216 | 0.43422336 |
| homeostatic | 9dpa | 61.58496726 | 76.77160229 | 69.17828477 | 0.314980671 |
| homeostatic | 9dpa | 10.01569338 | 35.97181608 | 22.99375473 | 1.845418147 |
| homeostatic | 9dpa | 10.01569338 | 35.97181608 | 22.99375473 | 1.845418147 |
| homeostatic | 9dpa | 24.45643194 | 8.842733325 | 16.64958264 | -1.464641413 |
| homeostatic | 9dpa | 81.04479533 | 74.65990378 | 77.85234955 | -0.122047117 |
| homeostatic | 9dpa | 290.1208619 | 339.2416287 | 314.6812453 | 0.227197446 |
| homeostatic | 9dpa | 89.09340155 | 95.08261356 | 92.08800756 | 0.101774402 |
| homeostatic | 9dpa | 67.49515429 | 58.92264787 | 63.20890108 | -0.201549555 |
| homeostatic | 9dpa | 82.98385643 | 65.73509563 | 74.35947603 | -0.339144719 |
| homeostatic | 9dpa | 82.83970365 | 91.14161555 | 86.9906596 | 0.141466663 |
| homeostatic | 9dpa | 1784.63975 | 1870.460954 | 1827.550352 | 0.06761118 |
| homeostatic | 9dpa | 51.59640896 | 69.26402332 | 60.43021614 | 0.42783781 |
| homeostatic | 9dpa | 32.50340939 | 25.81750275 | 29.16045607 | -0.341651989 |
| homeostatic | 9dpa | 73.14725211 | 20.87082394 | 47.00903803 | -1.806038257 |
| homeostatic | 9dpa | 24.06496314 | 64.2902252 | 44.17759417 | 1.418236712 |
| homeostatic | 9dpa | 38.2993847 | 64.37560444 | 51.33749457 | 0.747383728 |
| homeostatic | 9dpa | 92.21202963 | 115.2058657 | 103.7089477 | 0.320783955 |
| homeostatic | 9dpa | 143.1560283 | 114.7375087 | 128.9467685 | -0.323808764 |
| homeostatic | 9dpa | 90.81091081 | 105.5683215 | 98.18961617 | 0.214223934 |
| homeostatic | 9dpa | 23.9165295 | 30.88864759 | 27.40258855 | 0.370425611 |
| homeostatic | 9dpa | 44.98344074 | 52.73179161 | 48.85761617 | 0.217558642 |
| homeostatic | 9dpa | 168.8709861 | 190.837275 | 179.8541306 | 0.178864481 |
| homeostatic | 9dpa | 37.69291569 | 30.64585168 | 34.16938369 | -0.28761662 |
| homeostatic | 9dpa | 65.87241428 | 81.74973998 | 73.81107713 | 0.302636339 |
| homeostatic | 9dpa | 99.36027639 | 77.5912832 | 88.47577979 | -0.360253227 |
| homeostatic | 9dpa | 235.6572514 | 176.1405192 | 205.8988853 | -0.420221686 |
| homeostatic | 9dpa | 1020.446935 | 956.0100192 | 988.2284772 | -0.094689938 |
| homeostatic | 9dpa | 91.00983865 | 43.17690393 | 67.09337129 | -1.074035767 |
| homeostatic | 9dpa | 75.60767123 | 62.15389683 | 68.88078403 | -0.278053363 |
| homeostatic | 9dpa | 36.21680617 | 27.88746189 | 32.05213403 | -0.372228624 |
| homeostatic | 9dpa | 268.9277671 | 351.945445 | 310.4366061 | 0.387720651 |
| homeostatic | 9dpa | 43.0703424 | 116.6744642 | 79.87240331 | 1.436614372 |
| homeostatic | 9dpa | 447.164441 | 519.4899324 | 483.3271867 | 0.217526109 |
| homeostatic | 9dpa | 54.09486742 | 63.01986303 | 58.55736522 | 0.204795487 |
| homeostatic | 9dpa | 203.5934859 | 220.126961 | 211.8602234 | 0.113448058 |
| homeostatic | 9dpa | 21.8159174 | 60.03094787 | 40.92343263 | 1.46024609 |
| homeostatic | 9dpa | 341.1059844 | 358.0621327 | 349.5840586 | 0.075762774 |
| homeostatic | 9dpa | 56.87710514 | 44.8363704 | 50.85673777 | -0.349070301 |
| homeostatic | 9dpa | 374.2869478 | 350.7806296 | 362.5337887 | -0.08698754 |
| homeostatic | 9dpa | 87.96850161 | 136.4934016 | 112.2309516 | 0.631944071 |
| homeostatic | 9dpa | 1640.213819 | 1472.879381 | 1556.5466 | -0.155193817 |
| homeostatic | 9dpa | 81.73511569 | 22.90370366 | 52.31940968 | -1.836152624 |
| homeostatic | 9dpa | 38.10936055 | 180.3333712 | 109.2213659 | 2.24194064 |
| homeostatic | 9dpa | 435.16893 | 489.039961 | 462.1044455 | 0.168038361 |

| | | | | | |
|---|---|---|---|---|---|
| homeostatic | 9dpa | 167.7847221 | 131.8555682 | 149.8201452 | -0.35032931 |
| homeostatic | 9dpa | 167.7847221 | 131.8555682 | 149.8201452 | -0.35032931 |
| homeostatic | 9dpa | 160.7095667 | 196.7571878 | 178.7333773 | 0.29265439 |
| homeostatic | 9dpa | 172.2772256 | 148.9056842 | 160.5914549 | -0.207907165 |
| homeostatic | 9dpa | 32.67504632 | 37.98122716 | 35.32813674 | 0.213825532 |
| homeostatic | 9dpa | 94.84662648 | 53.23291119 | 74.03976883 | -0.831826037 |
| homeostatic | 9dpa | 76.49264219 | 68.35963344 | 72.42613781 | -0.165101863 |
| homeostatic | 9dpa | 43.52447954 | 59.03716753 | 51.28082353 | 0.437758779 |
| homeostatic | 9dpa | 48.86080437 | 35.93654785 | 42.39867611 | -0.439512842 |
| homeostatic | 9dpa | 59.7917606 | 75.17329885 | 67.48252972 | 0.32907666 |
| homeostatic | 9dpa | 28.53834214 | 22.09274915 | 25.31554564 | -0.382859148 |
| homeostatic | 9dpa | 508.8647592 | 601.0483966 | 554.9565779 | 0.239821254 |
| homeostatic | 9dpa | 667.1292613 | 705.5899316 | 686.3595964 | 0.077100679 |
| homeostatic | 9dpa | 198.8227193 | 177.7541316 | 188.2884254 | -0.16254694 |
| homeostatic | 9dpa | 82.22866942 | 63.83397553 | 73.03132248 | -0.361670032 |
| homeostatic | 9dpa | 8.054768632 | 38.21717448 | 23.13597156 | 2.24652238 |
| homeostatic | 9dpa | 33.09741611 | 26.88120156 | 29.98930884 | -0.308162353 |
| homeostatic | 9dpa | 13.35425785 | 47.11810961 | 30.23618373 | 1.819854065 |
| homeostatic | 9dpa | 513.0413307 | 486.337197 | 499.6892639 | -0.075565495 |
| homeostatic | 9dpa | 10.27952866 | 29.48504057 | 19.88228462 | 1.52116375 |
| homeostatic | 9dpa | 32.36788561 | 152.8206878 | 92.59428671 | 2.238964651 |
| homeostatic | 9dpa | 53.3081452 | 25.28660194 | 39.29737357 | -1.070469437 |
| homeostatic | 9dpa | 132.8860727 | 103.9152163 | 118.4006445 | -0.3578964 |
| homeostatic | 9dpa | 52.47717302 | 47.1935577 | 49.83536536 | -0.154099856 |
| homeostatic | 9dpa | 53.98759229 | 15.48235004 | 34.73497117 | -1.802893648 |
| homeostatic | 9dpa | 240.8299383 | 253.5971787 | 247.2135585 | 0.083803038 |
| homeostatic | 9dpa | 165.0644036 | 119.8943659 | 142.4793848 | -0.457980142 |
| homeostatic | 9dpa | 121.2152906 | 106.6190468 | 113.9171687 | -0.176434359 |
| homeostatic | 9dpa | 72.05362044 | 15.2799104 | 43.66676542 | -2.240050283 |
| homeostatic | 9dpa | 30.59686032 | 8.68226276 | 19.63956154 | -1.809459855 |
| homeostatic | 9dpa | 91.87123143 | 69.22471142 | 80.54797142 | -0.412549099 |
| homeostatic | 9dpa | 749.6212273 | 688.6341169 | 719.1276721 | -0.121268587 |
| homeostatic | 9dpa | 403.3796991 | 453.1059154 | 428.2428072 | 0.165796774 |
| homeostatic | 9dpa | 41.34286208 | 26.74498146 | 34.04392177 | -0.624753455 |
| homeostatic | 9dpa | 16.60902358 | 34.10679528 | 25.35790943 | 1.037990546 |
| homeostatic | 9dpa | 64.81502078 | 142.0327863 | 103.4239035 | 1.131713672 |
| homeostatic | 9dpa | 40.57739259 | 15.3578041 | 27.96759834 | -1.40576421 |
| homeostatic | 9dpa | 310.1935614 | 333.4596995 | 321.8266304 | 0.106846562 |
| homeostatic | 9dpa | 93.48606533 | 158.8766373 | 126.1813513 | 0.765239258 |
| homeostatic | 9dpa | 97.76110773 | 27.80943693 | 62.78527233 | -1.815767736 |
| homeostatic | 9dpa | 8528.386619 | 7074.541521 | 7801.46407 | -0.269721824 |
| homeostatic | 9dpa | 9.181052269 | 43.35254624 | 26.26679925 | 2.240638766 |
| homeostatic | 9dpa | 9.181052269 | 43.35254624 | 26.26679925 | 2.240638766 |
| homeostatic | 9dpa | 76.53728111 | 28.13577753 | 52.33652932 | -1.442555705 |
| homeostatic | 9dpa | 513.6172025 | 541.0498827 | 527.3335426 | 0.077823601 |

| | | | | | |
|---|---|---|---|---|---|
| homeostatic | 9dpa | 80.35640385 | 99.3693565 | 89.86288017 | 0.303888349 |
| homeostatic | 9dpa | 32.32784673 | 22.66612249 | 27.49698461 | -0.504413069 |
| homeostatic | 9dpa | 27.80123324 | 18.64847007 | 23.22485166 | -0.573545572 |
| homeostatic | 9dpa | 61.71779404 | 71.06559112 | 66.39169258 | 0.200675262 |
| homeostatic | 9dpa | 102.9207873 | 76.61573542 | 89.76826134 | -0.424962334 |
| homeostatic | 9dpa | 27707.42307 | 23925.94319 | 25816.68313 | -0.21166729 |
| homeostatic | 9dpa | 261.9775562 | 297.3489216 | 279.6632389 | 0.179388687 |
| homeostatic | 9dpa | 21.51817027 | 4.508097971 | 13.01313412 | -2.245967257 |
| homeostatic | 9dpa | 35.30816448 | 27.61742927 | 31.46279688 | -0.362796101 |
| homeostatic | 9dpa | 248.1700896 | 206.0865742 | 227.1283319 | -0.267010198 |
| homeostatic | 9dpa | 15.06525864 | 53.50098922 | 34.28312393 | 1.828316435 |
| homeostatic | 9dpa | 45.86875986 | 30.50745884 | 38.18810935 | -0.587986064 |
| homeostatic | 9dpa | 45.00776372 | 9.517095717 | 27.26242972 | -2.237448272 |
| homeostatic | 9dpa | 82.8273412 | 30.8701495 | 56.84874535 | -1.422870468 |
| homeostatic | 9dpa | 13317.70386 | 14498.71433 | 13908.20909 | 0.122513081 |
| homeostatic | 9dpa | 1298.265952 | 1337.916589 | 1318.091271 | 0.045262484 |
| homeostatic | 9dpa | 24.81255483 | 30.96443036 | 27.88849259 | 0.311595162 |
| homeostatic | 9dpa | 872.9660019 | 801.1808055 | 837.0734037 | -0.121643288 |
| homeostatic | 9dpa | 32.3612316 | 40.73616459 | 36.5486981 | 0.335803331 |
| homeostatic | 9dpa | 48.53519308 | 42.76657789 | 45.65088549 | -0.163728375 |
| homeostatic | 9dpa | 31.15993497 | 146.403293 | 88.78161397 | 2.232292259 |
| homeostatic | 9dpa | 42.79070775 | 24.91367459 | 33.85219117 | -0.777577962 |
| homeostatic | 9dpa | 1825.578702 | 1527.260157 | 1676.419429 | -0.257061709 |
| homeostatic | 9dpa | 419.2621512 | 375.7202702 | 397.4912107 | -0.155034602 |
| homeostatic | 9dpa | 44.38730431 | 34.93212502 | 39.65971467 | -0.35356724 |
| homeostatic | 9dpa | 31.91069022 | 15.36062118 | 23.6356557 | -1.054607997 |
| homeostatic | 9dpa | 39.55062228 | 30.48459282 | 35.01760755 | -0.385365242 |
| homeostatic | 9dpa | 190.978952 | 171.1586018 | 181.0687769 | -0.162560664 |
| homeostatic | 9dpa | 22.93782863 | 30.7573036 | 26.84756611 | 0.433229877 |
| homeostatic | 9dpa | 48.93395449 | 10.39462375 | 29.66428912 | -2.234545452 |
| homeostatic | 9dpa | 14.18889896 | 49.30244653 | 31.74567274 | 1.797516174 |
| homeostatic | 9dpa | 68.50715309 | 56.76189418 | 62.63452364 | -0.263346287 |
| homeostatic | 9dpa | 60.81632678 | 47.37562914 | 54.09597796 | -0.356911744 |
| homeostatic | 9dpa | 57.54141459 | 52.10089646 | 54.82115553 | -0.136152158 |
| homeostatic | 9dpa | 69.08749243 | 20.20295758 | 44.645225 | -1.770575427 |
| homeostatic | 9dpa | 54.2428378 | 24.89224404 | 39.56754092 | -1.126965879 |
| homeostatic | 9dpa | 50.06696276 | 56.41665564 | 53.2418092 | 0.163172904 |
| homeostatic | 9dpa | 163.8953805 | 125.5408047 | 144.7180926 | -0.384648533 |
| homeostatic | 9dpa | 566.005616 | 704.6252977 | 635.3154569 | 0.316066751 |
| homeostatic | 9dpa | 37.0762791 | 7.847429802 | 22.46185445 | -2.235121481 |
| homeostatic | 9dpa | 527.145983 | 570.9176381 | 549.0318105 | 0.114826903 |
| homeostatic | 9dpa | 50.38927488 | 19.32556906 | 34.85742197 | -1.38027947 |
| homeostatic | 9dpa | 35.6987462 | 21.64931275 | 28.67402947 | -0.732880484 |
| homeostatic | 9dpa | 119.6512269 | 65.66138408 | 92.65630547 | -0.86788131 |
| homeostatic | 9dpa | 58.20283312 | 21.67358628 | 39.9382097 | -1.427049711 |

| | | | | | |
|---|---|---|---|---|---|
| homeostatic | 9dpa | 238.0300438 | 224.9037069 | 231.4668754 | -0.084095322 |
| homeostatic | 9dpa | 62.97315434 | 23.7668716 | 43.37001297 | -1.406659248 |
| homeostatic | 9dpa | 2193.438487 | 2336.026171 | 2264.732329 | 0.091061261 |
| homeostatic | 9dpa | 1617.457363 | 1504.575492 | 1561.016428 | -0.105906003 |
| homeostatic | 9dpa | 42.42236594 | 12.35552777 | 27.38894686 | -1.774581507 |
| homeostatic | 9dpa | 1367.645108 | 1147.872349 | 1257.758728 | -0.253178598 |
| homeostatic | 9dpa | 31.30457115 | 11.42140577 | 21.36298846 | -1.456043313 |
| homeostatic | 9dpa | 39.73049776 | 24.73807246 | 32.23428511 | -0.675896436 |
| homeostatic | 9dpa | 42.27566144 | 73.02691983 | 57.65129064 | 0.788220444 |
| homeostatic | 9dpa | 174.9421577 | 213.2553896 | 194.0987736 | 0.285089954 |
| homeostatic | 9dpa | 46.29251263 | 61.61365463 | 53.95308363 | 0.414461712 |
| homeostatic | 9dpa | 126.0361474 | 144.7578502 | 135.3969988 | 0.204608755 |
| homeostatic | 9dpa | 17.01462978 | 25.07659203 | 21.04561091 | 0.567072951 |
| homeostatic | 9dpa | 61.51811616 | 78.59404452 | 70.05608034 | 0.354583987 |
| homeostatic | 9dpa | 105.3209184 | 48.38778135 | 76.8543499 | -1.123270248 |
| homeostatic | 9dpa | 36.70420509 | 13.56788991 | 25.1360475 | -1.43448638 |
| homeostatic | 9dpa | 91.32710983 | 33.91038002 | 62.61874493 | -1.427606634 |
| homeostatic | 9dpa | 85.2319939 | 115.6771265 | 100.4545602 | 0.442046101 |
| homeostatic | 9dpa | 37.56533499 | 45.03931492 | 41.30232495 | 0.267928864 |
| homeostatic | 9dpa | 250.6308634 | 235.9478733 | 243.2893684 | -0.091885846 |
| homeostatic | 9dpa | 72.73853186 | 38.99137947 | 55.86495566 | -0.899292027 |
| homeostatic | 9dpa | 5527.880903 | 5729.984106 | 5628.932505 | 0.052062219 |
| homeostatic | 9dpa | 53.24787539 | 59.34672898 | 56.29730218 | 0.161218634 |
| homeostatic | 9dpa | 42.2106245 | 47.34808319 | 44.77935384 | 0.158294916 |
| homeostatic | 9dpa | 1467.132284 | 1552.657374 | 1509.894829 | 0.082910308 |
| homeostatic | 9dpa | 193.3083529 | 167.7362064 | 180.5222797 | -0.206055191 |
| homeostatic | 9dpa | 147.0427724 | 118.28503 | 132.6639012 | -0.311014925 |
| homeostatic | 9dpa | 19.58955862 | 39.79401729 | 29.69178796 | 1.020299478 |
| homeostatic | 9dpa | 15.70331414 | 25.8077773 | 20.75554572 | 0.715106913 |
| homeostatic | 9dpa | 75.25467977 | 62.54362181 | 68.89915079 | -0.267269532 |
| homeostatic | 9dpa | 90.6114292 | 108.867146 | 99.73928763 | 0.266059053 |
| homeostatic | 9dpa | 24.43344925 | 18.60022603 | 21.51683764 | -0.383038986 |
| homeostatic | 9dpa | 58.50728915 | 33.94209947 | 46.22469431 | -0.78377584 |
| homeostatic | 9dpa | 50.58688635 | 38.92154884 | 44.7542176 | -0.388207155 |
| homeostatic | 9dpa | 164.8575332 | 216.1189179 | 190.4882255 | 0.387763775 |
| homeostatic | 9dpa | 2319.251774 | 2449.210807 | 2384.231291 | 0.078828779 |
| homeostatic | 9dpa | 25.58071144 | 53.56865982 | 39.57468563 | 1.067873896 |
| homeostatic | 9dpa | 341.5187094 | 290.7272024 | 316.1229559 | -0.231565229 |
| homeostatic | 9dpa | 96.31131576 | 105.1860333 | 100.7486745 | 0.127442483 |
| homeostatic | 9dpa | 63.70853333 | 37.52395079 | 50.61624206 | -0.765058949 |
| homeostatic | 9dpa | 21.82582468 | 74.95940116 | 48.39261292 | 1.779976999 |
| homeostatic | 9dpa | 21.82582468 | 74.95940116 | 48.39261292 | 1.779976999 |
| homeostatic | 9dpa | 165.5784333 | 199.674744 | 182.6265887 | 0.272863281 |
| homeostatic | 9dpa | 924.4650628 | 811.1814221 | 867.8232425 | -0.189718433 |
| homeostatic | 9dpa | 106.3410972 | 81.48313578 | 93.91211647 | -0.381640092 |

| | | | | | |
|---|---|---|---|---|---|
| homeostatic | 9dpa | 143.1948935 | 30.71089107 | 86.95289228 | -2.221434316 |
| homeostatic | 9dpa | 48.97695228 | 60.52181829 | 54.74938528 | 0.302473874 |
| homeostatic | 9dpa | 71.58878183 | 34.52948305 | 53.05913244 | -1.048354877 |
| homeostatic | 9dpa | 28.15686436 | 33.56225257 | 30.85955846 | 0.234369411 |
| homeostatic | 9dpa | 4492.877118 | 4722.842406 | 4607.859762 | 0.071799913 |
| homeostatic | 9dpa | 63.37443599 | 30.36700925 | 46.87072262 | -1.059017736 |
| homeostatic | 9dpa | 661.7551015 | 614.365885 | 638.0604933 | -0.109825085 |
| homeostatic | 9dpa | 714.1395083 | 813.4976222 | 763.8185652 | 0.188839621 |
| homeostatic | 9dpa | 167.4612639 | 194.5187165 | 180.9899902 | 0.218082478 |
| homeostatic | 9dpa | 91.1890258 | 34.67589148 | 62.93245864 | -1.393637946 |
| homeostatic | 9dpa | 46.22758465 | 52.19576576 | 49.2116752 | 0.180449171 |
| homeostatic | 9dpa | 197.4203153 | 228.1936264 | 212.8069708 | 0.209417511 |
| homeostatic | 9dpa | 23.70566897 | 29.64450748 | 26.67508822 | 0.308825146 |
| homeostatic | 9dpa | 18.09593925 | 28.45663899 | 23.27628912 | 0.650791314 |
| homeostatic | 9dpa | 63.39813964 | 54.30306474 | 58.85060219 | -0.219476819 |
| homeostatic | 9dpa | 22.79569529 | 39.59855081 | 31.19712305 | 0.792749427 |
| homeostatic | 9dpa | 530.1904283 | 482.3918253 | 506.2911268 | -0.133821835 |
| homeostatic | 9dpa | 25.91782222 | 30.02749143 | 27.97265683 | 0.212007075 |
| homeostatic | 9dpa | 33.74845217 | 70.97565508 | 52.36205363 | 1.072608742 |
| homeostatic | 9dpa | 35.77465548 | 30.64727755 | 33.21096652 | -0.222075298 |
| homeostatic | 9dpa | 105.6569195 | 30.55488625 | 68.10590289 | -1.787771901 |
| homeostatic | 9dpa | 40.59765355 | 29.77073011 | 35.18419183 | -0.444261536 |
| homeostatic | 9dpa | 23.61299946 | 5.008997746 | 14.3109986 | -2.2290376 |
| homeostatic | 9dpa | 32.73873702 | 152.3173057 | 92.52802135 | 2.218118149 |
| homeostatic | 9dpa | 25.26028759 | 54.02574466 | 39.64301612 | 1.097697168 |
| homeostatic | 9dpa | 29.80980459 | 6.344730478 | 18.07726754 | -2.225875701 |
| homeostatic | 9dpa | 277.9703499 | 258.9211386 | 268.4457442 | -0.108314872 |
| homeostatic | 9dpa | 337.1543903 | 411.487431 | 374.3209106 | 0.288155383 |
| homeostatic | 9dpa | 370.8126209 | 254.3567746 | 312.5846978 | -0.54353219 |
| homeostatic | 9dpa | 61.45515922 | 13.19806889 | 37.32661405 | -2.219964401 |
| homeostatic | 9dpa | 158.4924227 | 130.7083592 | 144.600391 | -0.281624687 |
| homeostatic | 9dpa | 24.9011921 | 17.80951695 | 21.35535452 | -0.469335679 |
| homeostatic | 9dpa | 140.0928988 | 107.5817659 | 123.8373323 | -0.379739172 |
| homeostatic | 9dpa | 96.14985052 | 81.55871939 | 88.85428495 | -0.23700101 |
| homeostatic | 9dpa | 70.46060679 | 33.04792492 | 51.75426586 | -1.092905555 |
| homeostatic | 9dpa | 101.0112026 | 68.15729071 | 84.58424666 | -0.567057749 |
| homeostatic | 9dpa | 140.6934432 | 81.11080987 | 110.9021265 | -0.795764328 |
| homeostatic | 9dpa | 156.3951586 | 122.2102225 | 139.3026906 | -0.355068553 |
| homeostatic | 9dpa | 32.69031507 | 24.80032027 | 28.74531767 | -0.389694686 |
| homeostatic | 9dpa | 258.4339653 | 233.5774006 | 246.0056829 | -0.146152851 |
| homeostatic | 9dpa | 36.55200373 | 27.18965364 | 31.87082868 | -0.437942104 |
| homeostatic | 9dpa | 97.75791761 | 128.7974378 | 113.2776777 | 0.398702201 |
| homeostatic | 9dpa | 70.70523588 | 100.5129853 | 85.60911058 | 0.509756679 |
| homeostatic | 9dpa | 103.7753024 | 89.28229524 | 96.5287988 | -0.21964996 |
| homeostatic | 9dpa | 57.91507671 | 45.71006569 | 51.8125712 | -0.348607143 |

| | | | | | |
|---|---|---|---|---|---|
| homeostatic | 9dpa | 83.87862748 | 39.49776645 | 61.68819696 | -1.087079677 |
| homeostatic | 9dpa | 54.13999147 | 179.2181324 | 116.6790619 | 1.727225936 |
| homeostatic | 9dpa | 17.92835599 | 61.20949316 | 39.56892457 | 1.772072622 |
| homeostatic | 9dpa | 58.75822749 | 100.6089577 | 79.68359261 | 0.777572679 |
| homeostatic | 9dpa | 147.1454027 | 159.1699323 | 153.1576675 | 0.102894653 |
| homeostatic | 9dpa | 566.0962308 | 585.4552559 | 575.7757434 | 0.049966052 |
| homeostatic | 9dpa | 40.94597036 | 50.821947 | 45.88395868 | 0.306643632 |
| homeostatic | 9dpa | 336.0389055 | 390.4068579 | 363.2228817 | 0.215247434 |
| homeostatic | 9dpa | 37.42271377 | 45.38267083 | 41.4026923 | 0.274900066 |
| homeostatic | 9dpa | 417.0976477 | 378.8876839 | 397.9926658 | -0.134031879 |
| homeostatic | 9dpa | 231.0121855 | 211.8314164 | 221.421801 | -0.125454301 |
| homeostatic | 9dpa | 866.1942739 | 794.5207882 | 830.3575311 | -0.125255438 |
| homeostatic | 9dpa | 71.91643311 | 61.43162194 | 66.67402752 | -0.225105025 |
| homeostatic | 9dpa | 45.53474401 | 32.36088149 | 38.94781275 | -0.49905719 |
| homeostatic | 9dpa | 62.55725687 | 70.99807004 | 66.77766345 | 0.182636946 |
| homeostatic | 9dpa | 351.5887726 | 285.9276722 | 318.7582224 | -0.296435782 |
| homeostatic | 9dpa | 285.9601239 | 251.4661338 | 268.7131289 | -0.185628657 |
| homeostatic | 9dpa | 57.8587212 | 93.93080773 | 75.89476447 | 0.697995582 |
| homeostatic | 9dpa | 22.36064655 | 36.91449061 | 29.63756858 | 0.726246056 |
| homeostatic | 9dpa | 83.19962599 | 152.9043876 | 118.0520068 | 0.877683761 |
| homeostatic | 9dpa | 90.74520778 | 164.3294169 | 127.5373123 | 0.856871131 |
| homeostatic | 9dpa | 86.04698585 | 62.92702645 | 74.48700615 | -0.448326434 |
| homeostatic | 9dpa | 76.83420243 | 34.92164616 | 55.8779243 | -1.140238085 |
| homeostatic | 9dpa | 787.6189852 | 961.9949121 | 874.8069487 | 0.287804201 |
| homeostatic | 9dpa | 28.93795554 | 22.44553756 | 25.69174655 | -0.36536575 |
| homeostatic | 9dpa | 31.01597104 | 22.75534871 | 26.88565988 | -0.445261427 |
| homeostatic | 9dpa | 77.79936965 | 94.42829162 | 86.11383063 | 0.282849457 |
| homeostatic | 9dpa | 35.20201688 | 48.37615292 | 41.7890849 | 0.454437506 |
| homeostatic | 9dpa | 81.38266928 | 91.80320104 | 86.59293516 | 0.179156767 |
| homeostatic | 9dpa | 51.28523762 | 19.27978079 | 35.28250921 | -1.412217721 |
| homeostatic | 9dpa | 73.48879175 | 90.36556292 | 81.92717734 | 0.297089431 |
| homeostatic | 9dpa | 65.28517408 | 18.9470889 | 42.11613149 | -1.787750568 |
| homeostatic | 9dpa | 239.7485043 | 180.2717282 | 210.0101163 | -0.413986744 |
| homeostatic | 9dpa | 24.09220856 | 39.15913285 | 31.6256707 | 0.702430403 |
| homeostatic | 9dpa | 13.25139356 | 61.27921384 | 37.2653037 | 2.209453507 |
| homeostatic | 9dpa | 136.0384757 | 104.3509666 | 120.1947212 | -0.383129977 |
| homeostatic | 9dpa | 399.3821187 | 425.7940113 | 412.588065 | 0.087766702 |
| homeostatic | 9dpa | 33.61869506 | 71.95428553 | 52.7864903 | 1.098686446 |
| homeostatic | 9dpa | 1232.169901 | 1347.361851 | 1289.765876 | 0.129626797 |
| homeostatic | 9dpa | 64.78750764 | 81.16582564 | 72.97666664 | 0.329702416 |
| homeostatic | 9dpa | 153.0469822 | 143.499465 | 148.2732236 | -0.088810833 |
| homeostatic | 9dpa | 119.9157862 | 64.68643742 | 92.30111181 | -0.888555399 |
| homeostatic | 9dpa | 149.5326858 | 106.3534066 | 127.9430462 | -0.493868087 |
| homeostatic | 9dpa | 29.42034034 | 17.56107316 | 23.49070675 | -0.744101405 |
| homeostatic | 9dpa | 50.34830877 | 43.02182537 | 46.68506707 | -0.230649662 |

| | | | | | |
|---|---|---|---|---|---|
| homeostatic | 9dpa | 35.29959983 | 55.71029233 | 45.50494608 | 0.657973193 |
| homeostatic | 9dpa | 30.13715991 | 18.03731296 | 24.08723644 | -0.745361093 |
| homeostatic | 9dpa | 52.85699031 | 85.56338921 | 69.21018976 | 0.696785296 |
| homeostatic | 9dpa | 142.2018266 | 163.0875305 | 152.6446786 | 0.203591792 |
| homeostatic | 9dpa | 94.03345092 | 64.25476586 | 79.14410839 | -0.547220206 |
| homeostatic | 9dpa | 85.52042302 | 111.5494277 | 98.53492538 | 0.383637252 |
| homeostatic | 9dpa | 32.85007954 | 26.1423657 | 29.49622262 | -0.321221958 |
| homeostatic | 9dpa | 151.9533691 | 86.67678501 | 119.315077 | -0.810244598 |
| homeostatic | 9dpa | 47.99492298 | 55.92803317 | 51.96147808 | 0.210910372 |
| homeostatic | 9dpa | 22.05090263 | 12.51349445 | 17.28219854 | -0.823300348 |
| homeostatic | 9dpa | 82.4350776 | 31.00078937 | 56.71793349 | -1.408565193 |
| homeostatic | 9dpa | 284.084154 | 368.260769 | 326.1724615 | 0.375356545 |
| homeostatic | 9dpa | 255.5186054 | 404.3051162 | 329.9118608 | 0.662375243 |
| homeostatic | 9dpa | 60.42016832 | 66.71648988 | 63.5683291 | 0.128602335 |
| homeostatic | 9dpa | 131.7167982 | 102.5737729 | 117.1452856 | -0.3657413 |
| homeostatic | 9dpa | 41.15232415 | 73.99529067 | 57.57380741 | 0.845738148 |
| homeostatic | 9dpa | 59.65637928 | 53.06797039 | 56.36217483 | -0.159729157 |
| homeostatic | 9dpa | 765.5921346 | 823.541906 | 794.5670203 | 0.104750869 |
| homeostatic | 9dpa | 331.266867 | 343.3695763 | 337.3182217 | 0.054616958 |
| homeostatic | 9dpa | 354.4561971 | 399.8751372 | 377.1656671 | 0.173611953 |
| homeostatic | 9dpa | 40.69705301 | 36.55234325 | 38.62469813 | -0.172830545 |
| homeostatic | 9dpa | 55288.31692 | 60218.84749 | 57753.58221 | 0.123249809 |
| homeostatic | 9dpa | 45.34411988 | 39.28888109 | 42.31650049 | -0.21967333 |
| homeostatic | 9dpa | 9.181052269 | 42.35074669 | 25.76589948 | 2.20689523 |
| homeostatic | 9dpa | 30.67663423 | 24.63270241 | 27.65466832 | -0.307495081 |
| homeostatic | 9dpa | 53.62361198 | 15.42767179 | 34.52564189 | -1.798201071 |
| homeostatic | 9dpa | 76.16061398 | 65.13672265 | 70.64866832 | -0.221344049 |
| homeostatic | 9dpa | 17.79144576 | 37.56031705 | 27.6758814 | 1.078462333 |
| homeostatic | 9dpa | 46.39420311 | 13.26319262 | 29.82869787 | -1.805847583 |
| homeostatic | 9dpa | 19.94378688 | 36.31712864 | 28.13045776 | 0.865968668 |
| homeostatic | 9dpa | 72.98754586 | 119.7514363 | 96.3694911 | 0.714178297 |
| homeostatic | 9dpa | 109.327071 | 131.8744431 | 120.6007571 | 0.27299247 |
| homeostatic | 9dpa | 83.36963462 | 68.27697695 | 75.82330579 | -0.28916336 |
| homeostatic | 9dpa | 2769.536396 | 2896.988146 | 2833.262271 | 0.065931206 |
| homeostatic | 9dpa | 40.92498503 | 34.83106242 | 37.87802373 | -0.252071081 |
| homeostatic | 9dpa | 25.09121438 | 17.88390739 | 21.48756088 | -0.490746487 |
| homeostatic | 9dpa | 52.48232759 | 46.61642957 | 49.54937858 | -0.180368795 |
| homeostatic | 9dpa | 39.715925 | 84.33744547 | 62.02668524 | 1.087284463 |
| homeostatic | 9dpa | 98.83056101 | 86.70547242 | 92.76801672 | -0.189478102 |
| homeostatic | 9dpa | 81.61852053 | 90.48150515 | 86.05001284 | 0.144955823 |
| homeostatic | 9dpa | 52.82585166 | 59.88744084 | 56.35664625 | 0.17094147 |
| homeostatic | 9dpa | 86.43380073 | 114.2886984 | 100.3612495 | 0.400829192 |
| homeostatic | 9dpa | 149.2762765 | 170.6744504 | 159.9753634 | 0.194427258 |
| homeostatic | 9dpa | 47.19408103 | 22.36945136 | 34.7817662 | -1.080292173 |
| homeostatic | 9dpa | 43.43089255 | 29.57050377 | 36.50069816 | -0.55058941 |

| | | | | | |
|---|---|---|---|---|---|
| homeostatic | 9dpa | 24.40042815 | 16.72169358 | 20.56106087 | -0.557618932 |
| homeostatic | 9dpa | 87578.29748 | 98953.38347 | 93265.84048 | 0.176174521 |
| homeostatic | 9dpa | 25.779573 | 19.08350122 | 22.43153711 | -0.439122577 |
| homeostatic | 9dpa | 58.49037421 | 125.3205984 | 91.90548631 | 1.098793359 |
| homeostatic | 9dpa | 66.7511145 | 42.38755495 | 54.56933472 | -0.65211046 |
| homeostatic | 9dpa | 88.5851771 | 67.17215263 | 77.87866487 | -0.396533662 |
| homeostatic | 9dpa | 202.1360773 | 163.1308182 | 182.6334478 | -0.307829832 |
| homeostatic | 9dpa | 38.4693025 | 46.69431067 | 42.58180658 | 0.274955109 |
| homeostatic | 9dpa | 112.5617765 | 97.20844358 | 104.8851101 | -0.216938052 |
| homeostatic | 9dpa | 66.02430291 | 85.24891094 | 75.63660692 | 0.363599121 |
| homeostatic | 9dpa | 40.54200928 | 69.59059432 | 55.0663018 | 0.778939867 |
| homeostatic | 9dpa | 47.12590252 | 37.72131068 | 42.4236066 | -0.327663235 |
| homeostatic | 9dpa | 8.068197449 | 27.76873328 | 17.91846537 | 1.784936783 |
| homeostatic | 9dpa | 33.17413365 | 7.179563436 | 20.17684854 | -2.202531827 |
| homeostatic | 9dpa | 37.8200355 | 58.8335611 | 48.3267983 | 0.638146152 |
| homeostatic | 9dpa | 337.3559547 | 303.7038769 | 320.5299158 | -0.150347729 |
| homeostatic | 9dpa | 573.7677283 | 544.5203964 | 559.1440624 | -0.070420322 |
| homeostatic | 9dpa | 32.93956623 | 15.59900679 | 24.26928651 | -1.077602534 |
| homeostatic | 9dpa | 80.83470626 | 60.93278661 | 70.88374643 | -0.409081192 |
| homeostatic | 9dpa | 23.02036188 | 41.75911929 | 32.38974059 | 0.858431889 |
| homeostatic | 9dpa | 39.66346367 | 15.09069535 | 27.37707951 | -1.39799689 |
| homeostatic | 9dpa | 36.93212551 | 8.032209262 | 22.48216739 | -2.200580788 |
| homeostatic | 9dpa | 99.29343912 | 79.54916874 | 89.42130393 | -0.322444055 |
| homeostatic | 9dpa | 73.66146655 | 59.14242466 | 66.4019456 | -0.308852873 |
| homeostatic | 9dpa | 80.29961023 | 87.72473022 | 84.01217023 | 0.120714965 |
| homeostatic | 9dpa | 18.18999986 | 26.43808048 | 22.31404017 | 0.532092715 |
| homeostatic | 9dpa | 188.0859419 | 173.6751851 | 180.8805635 | -0.120438769 |
| homeostatic | 9dpa | 276.96161 | 244.3993266 | 260.6804683 | -0.176447929 |
| homeostatic | 9dpa | 234.9354808 | 251.5586609 | 243.2470708 | 0.090655466 |
| homeostatic | 9dpa | 143.6830834 | 134.7095982 | 139.1963408 | -0.095113661 |
| homeostatic | 9dpa | 80.26376279 | 99.58668717 | 89.92522498 | 0.313318205 |
| homeostatic | 9dpa | 30.44152536 | 18.61741803 | 24.5294717 | -0.700502736 |
| homeostatic | 9dpa | 762.1639272 | 681.2405049 | 721.7022161 | -0.162220739 |
| homeostatic | 9dpa | 782.6801403 | 823.0521071 | 802.8661237 | 0.073311578 |
| homeostatic | 9dpa | 438.250773 | 417.154388 | 427.7025805 | -0.076770601 |
| homeostatic | 9dpa | 479.9574564 | 496.6580359 | 488.3077462 | 0.051406962 |
| homeostatic | 9dpa | 48722.75194 | 54468.74522 | 51595.74858 | 0.160836485 |
| homeostatic | 9dpa | 62.72768245 | 13.70200404 | 38.21484324 | -2.194371388 |
| homeostatic | 9dpa | 1436.073653 | 1547.632216 | 1491.852935 | 0.10906305 |
| homeostatic | 9dpa | 133.0987648 | 169.5622263 | 151.3304955 | 0.352038265 |
| homeostatic | 9dpa | 17.8788824 | 36.08647182 | 26.98267711 | 1.013534142 |
| homeostatic | 9dpa | 52135.87697 | 57780.95112 | 54958.41404 | 0.148315554 |
| homeostatic | 9dpa | 91.80002911 | 42.72179125 | 67.26091018 | -1.101503862 |
| homeostatic | 9dpa | 257.5026511 | 330.35737 | 293.9300105 | 0.359099178 |
| homeostatic | 9dpa | 59.23812233 | 51.82313135 | 55.53062684 | -0.182023394 |

| | | | | | |
|---|---|---|---|---|---|
| homeostatic | 9dpa | 99.72764217 | 60.51143425 | 80.11953821 | -0.720457895 |
| homeostatic | 9dpa | 21.07923831 | 14.43783848 | 17.75853839 | -0.55715597 |
| homeostatic | 9dpa | 11.87342928 | 30.33310917 | 21.10326922 | 1.351713338 |
| homeostatic | 9dpa | 125.443235 | 143.2666121 | 134.3549235 | 0.19705393 |
| homeostatic | 9dpa | 212.4062119 | 164.477673 | 188.4419425 | -0.369968224 |
| homeostatic | 9dpa | 191.461939 | 173.2731128 | 182.3675259 | -0.137785346 |
| homeostatic | 9dpa | 322.7831933 | 359.2924793 | 341.0378363 | 0.155572649 |
| homeostatic | 9dpa | 58.57646213 | 22.23279404 | 40.40462808 | -1.399984819 |
| homeostatic | 9dpa | 63.70713022 | 50.60037878 | 57.1537545 | -0.332215167 |
| homeostatic | 9dpa | 569.0434322 | 449.8128744 | 509.4281533 | -0.33801645 |
| homeostatic | 9dpa | 45963.36339 | 49821.77558 | 47892.56948 | 0.116299142 |
| homeostatic | 9dpa | 72.75453021 | 66.81054198 | 69.78253609 | -0.138420762 |
| homeostatic | 9dpa | 35.13454798 | 60.08080772 | 47.60767785 | 0.775546127 |
| homeostatic | 9dpa | 54.13721545 | 26.03359154 | 40.0854035 | -1.054693566 |
| homeostatic | 9dpa | 28.13666056 | 20.99069624 | 24.5636784 | -0.406997109 |
| homeostatic | 9dpa | 131.3253729 | 110.3204323 | 120.8229026 | -0.256420751 |
| homeostatic | 9dpa | 131.3253729 | 110.3204323 | 120.8229026 | -0.256420751 |
| homeostatic | 9dpa | 131.3253729 | 110.3204323 | 120.8229026 | -0.256420751 |
| homeostatic | 9dpa | 131.3253729 | 110.3204323 | 120.8229026 | -0.256420751 |
| homeostatic | 9dpa | 88.5294095 | 66.50236663 | 77.51588807 | -0.415844157 |
| homeostatic | 9dpa | 24.39080839 | 13.29431468 | 18.84256153 | -0.861885782 |
| homeostatic | 9dpa | 87.4695167 | 78.9968348 | 83.23317575 | -0.139727461 |
| homeostatic | 9dpa | 26.45363961 | 31.31267609 | 28.88315785 | 0.247685876 |
| homeostatic | 9dpa | 293.4444969 | 318.5170799 | 305.9807884 | 0.114785586 |
| homeostatic | 9dpa | 2323.273104 | 1924.627642 | 2123.950373 | -0.271851331 |
| homeostatic | 9dpa | 50.77732355 | 45.20865002 | 47.99298679 | -0.167410186 |
| homeostatic | 9dpa | 402.3272473 | 366.5801656 | 384.4537065 | -0.134875972 |
| homeostatic | 9dpa | 39.27717118 | 48.40225177 | 43.83971147 | 0.298634866 |
| homeostatic | 9dpa | 7.794937386 | 26.70006346 | 17.24750042 | 1.776544909 |
| homeostatic | 9dpa | 33.30277165 | 43.85488714 | 38.5788294 | 0.396707257 |
| homeostatic | 9dpa | 204.372399 | 224.6000326 | 214.4862158 | 0.136249059 |
| homeostatic | 9dpa | 31.69980761 | 12.25126165 | 21.97553463 | -1.372328443 |
| homeostatic | 9dpa | 6.235949909 | 28.55899531 | 17.39747261 | 2.195857999 |
| homeostatic | 9dpa | 176.0442542 | 200.135287 | 188.0897706 | 0.180152605 |
| homeostatic | 9dpa | 28.68247721 | 22.1266597 | 25.40456845 | -0.381944849 |
| homeostatic | 9dpa | 51.94504086 | 11.35372822 | 31.64938454 | -2.190397797 |
| homeostatic | 9dpa | 164.7472694 | 191.4442897 | 178.0957796 | 0.218284446 |
| homeostatic | 9dpa | 56.37978647 | 16.30065997 | 36.34022322 | -1.78979191 |
| homeostatic | 9dpa | 240.5193917 | 464.4574746 | 352.4884331 | 0.949704722 |
| homeostatic | 9dpa | 894.5188876 | 959.3062541 | 926.9125709 | 0.102084911 |
| homeostatic | 9dpa | 31.78895573 | 56.29556089 | 44.04225831 | 0.821785724 |
| homeostatic | 9dpa | 80.11666968 | 136.6473451 | 108.3820074 | 0.76945202 |
| homeostatic | 9dpa | 549.8837293 | 466.0478392 | 507.9657843 | -0.238157973 |
| homeostatic | 9dpa | 333.2310425 | 366.5876847 | 349.9093636 | 0.14199561 |
| homeostatic | 9dpa | 25.42138686 | 31.44509134 | 28.4332391 | 0.309619324 |

| | | | | | |
|---|---|---|---|---|---|
| homeostatic | 9dpa | 23.37995442 | 30.8487699 | 27.11436216 | 0.388240821 |
| homeostatic | 9dpa | 22.45532544 | 13.96666418 | 18.21099481 | -0.690049612 |
| homeostatic | 9dpa | 492.579658 | 534.2876085 | 513.4336332 | 0.116709667 |
| homeostatic | 9dpa | 43.05650771 | 16.32340631 | 29.68995701 | -1.397613537 |
| homeostatic | 9dpa | 50.72370862 | 45.69160808 | 48.20765835 | -0.163869193 |
| homeostatic | 9dpa | 75.81166758 | 22.17395527 | 48.99281143 | -1.772129913 |
| homeostatic | 9dpa | 27.60068468 | 10.49585015 | 19.04826742 | -1.391182121 |
| homeostatic | 9dpa | 150.2761008 | 202.3452345 | 176.3106676 | 0.429039852 |
| homeostatic | 9dpa | 21.74455842 | 32.63110721 | 27.18783281 | 0.574921738 |
| homeostatic | 9dpa | 30.58666496 | 37.13248069 | 33.85957282 | 0.276433655 |
| homeostatic | 9dpa | 140.5506246 | 123.6016633 | 132.0761439 | -0.186077683 |
| homeostatic | 9dpa | 30.91270455 | 34.66124197 | 32.78697326 | 0.1623192 |
| homeostatic | 9dpa | 9.094093617 | 41.47065378 | 25.2823737 | 2.188982567 |
| homeostatic | 9dpa | 368.0909538 | 350.2744554 | 359.1827046 | -0.068244676 |
| homeostatic | 9dpa | 62.51808495 | 71.94638363 | 67.23223429 | 0.197733983 |
| homeostatic | 9dpa | 182.9736263 | 164.1926487 | 173.5831375 | -0.155763197 |
| homeostatic | 9dpa | 797.7609855 | 763.6253504 | 780.693168 | -0.05916412 |
| homeostatic | 9dpa | 35.14711006 | 39.45642312 | 37.30176659 | 0.165161231 |
| homeostatic | 9dpa | 5796.22808 | 6204.088962 | 6000.158521 | 0.098296947 |
| homeostatic | 9dpa | 55.22994636 | 43.38701087 | 49.30847862 | -0.340647449 |
| homeostatic | 9dpa | 117.8468239 | 129.2137975 | 123.5303107 | 0.134257417 |
| homeostatic | 9dpa | 15.84034783 | 42.26560032 | 29.05297408 | 1.416491852 |
| homeostatic | 9dpa | 5077.243251 | 4911.694521 | 4994.468886 | -0.048141547 |
| homeostatic | 9dpa | 35.53543625 | 7.795967814 | 21.66570203 | -2.188483289 |
| homeostatic | 9dpa | 25.30116462 | 5.509897521 | 15.40553107 | -2.191800233 |
| homeostatic | 9dpa | 3009.655733 | 2579.631342 | 2794.643538 | -0.222147573 |
| homeostatic | 9dpa | 88.31943093 | 96.30993299 | 92.31468196 | 0.121252802 |
| homeostatic | 9dpa | 85.20246398 | 32.65631661 | 58.92939029 | -1.382416991 |
| homeostatic | 9dpa | 15.33394389 | 69.75132094 | 42.54263241 | 2.183795484 |
| homeostatic | 9dpa | 99.1501241 | 83.85156324 | 91.50084367 | -0.238690618 |
| homeostatic | 9dpa | 213.5914543 | 224.0497943 | 218.8206243 | 0.064618089 |
| homeostatic | 9dpa | 124.3811372 | 67.05652648 | 95.71883182 | -0.891116689 |
| homeostatic | 9dpa | 34.79906395 | 25.09060398 | 29.94483397 | -0.466025386 |
| homeostatic | 9dpa | 101.9813169 | 29.29119553 | 65.63625624 | -1.801103116 |
| homeostatic | 9dpa | 52.32651465 | 46.83304514 | 49.57977989 | -0.17326383 |
| homeostatic | 9dpa | 329.2203445 | 366.0991348 | 347.6597397 | 0.153877858 |
| homeostatic | 9dpa | 83.87113283 | 100.1537653 | 92.01244909 | 0.248838406 |
| homeostatic | 9dpa | 4381.476684 | 3954.466719 | 4167.971702 | -0.147787581 |
| homeostatic | 9dpa | 61.4463847 | 53.28298186 | 57.36468328 | -0.186234873 |
| homeostatic | 9dpa | 255.6251743 | 230.1439432 | 242.8845588 | -0.151167616 |
| homeostatic | 9dpa | 23.8726479 | 40.77938108 | 32.32601449 | 0.772825389 |
| homeostatic | 9dpa | 671.4852612 | 636.356181 | 653.9207211 | -0.080423862 |
| homeostatic | 9dpa | 138.4913195 | 75.27498979 | 106.8831546 | -0.880666181 |
| homeostatic | 9dpa | 46.1157389 | 10.15236068 | 28.13404979 | -2.184474492 |
| homeostatic | 9dpa | 58.60686007 | 40.35351831 | 49.48018919 | -0.539942667 |

| | | | | | |
|---|---|---|---|---|---|
| homeostatic | 9dpa | 90.82541858 | 83.4830487 | 87.15423364 | -0.124250315 |
| homeostatic | 9dpa | 26.33896464 | 32.93807568 | 29.63852016 | 0.323001181 |
| homeostatic | 9dpa | 265.855936 | 251.8031017 | 258.8295188 | -0.085669079 |
| homeostatic | 9dpa | 127.3007407 | 135.8642921 | 131.5825164 | 0.099708378 |
| homeostatic | 9dpa | 28.83383069 | 21.14338423 | 24.98860746 | -0.426025975 |
| homeostatic | 9dpa | 101.5143432 | 117.8828752 | 109.6986092 | 0.213416917 |
| homeostatic | 9dpa | 126.2445338 | 148.1687312 | 137.2066325 | 0.231062034 |
| homeostatic | 9dpa | 62.51926023 | 71.67326192 | 67.09626107 | 0.201047462 |
| homeostatic | 9dpa | 250.2101657 | 217.4092726 | 233.8097192 | -0.202755415 |
| homeostatic | 9dpa | 59.1325495 | 79.04495617 | 69.08875284 | 0.417506041 |
| homeostatic | 9dpa | 93.36973196 | 35.6812128 | 64.52547238 | -1.386950036 |
| homeostatic | 9dpa | 25.37850833 | 29.94347145 | 27.66098989 | 0.229548874 |
| homeostatic | 9dpa | 136.4912905 | 81.62365624 | 109.0574734 | -0.739131349 |
| homeostatic | 9dpa | 61.79542575 | 23.71738814 | 42.75640695 | -1.383032078 |
| homeostatic | 9dpa | 39.98837326 | 66.69389853 | 53.34113589 | 0.737377385 |
| homeostatic | 9dpa | 45.1490619 | 36.71064076 | 40.92985133 | -0.286479013 |
| homeostatic | 9dpa | 28.53884952 | 74.40951415 | 51.47418183 | 1.382891257 |
| homeostatic | 9dpa | 812.1189195 | 858.7690213 | 835.4439704 | 0.082785639 |
| homeostatic | 9dpa | 113.3131424 | 65.79150177 | 89.55232209 | -0.786317912 |
| homeostatic | 9dpa | 541.4502304 | 441.6345786 | 491.5424045 | -0.292998414 |
| homeostatic | 9dpa | 69.30072412 | 42.5987648 | 55.94974446 | -0.699490865 |
| homeostatic | 9dpa | 16198.6681 | 17208.54727 | 16703.60769 | 0.087274311 |
| homeostatic | 9dpa | 59447.46193 | 65196.58676 | 62322.02434 | 0.133180815 |
| homeostatic | 9dpa | 29.60099452 | 35.84276634 | 32.72188043 | 0.273289914 |
| homeostatic | 9dpa | 135.8990897 | 145.1159603 | 140.507525 | 0.102346292 |
| homeostatic | 9dpa | 84.06220539 | 71.49802205 | 77.78011372 | -0.241496958 |
| homeostatic | 9dpa | 31.32845183 | 26.45244563 | 28.89044873 | -0.223839251 |
| homeostatic | 9dpa | 18.4830107 | 4.060944273 | 11.27197749 | -2.188296893 |
| homeostatic | 9dpa | 54.88057002 | 20.5967306 | 37.73865031 | -1.415455332 |
| homeostatic | 9dpa | 69.77233007 | 79.40159433 | 74.5869622 | 0.175342994 |
| homeostatic | 9dpa | 31.58167964 | 25.59653532 | 28.58910748 | -0.318079688 |
| homeostatic | 9dpa | 53.58442547 | 45.15041135 | 49.36741841 | -0.242096704 |
| homeostatic | 9dpa | 31015.67222 | 33954.62003 | 32485.14613 | 0.130598929 |
| homeostatic | 9dpa | 174.8293224 | 164.636544 | 169.7329332 | -0.08268119 |
| homeostatic | 9dpa | 46.86505814 | 10.39033907 | 28.62769861 | -2.176732362 |
| homeostatic | 9dpa | 68.40719181 | 75.87155015 | 72.13937098 | 0.137462769 |
| homeostatic | 9dpa | 133.7162813 | 96.56677007 | 115.1415257 | -0.466208768 |
| homeostatic | 9dpa | 71.4196053 | 52.10113651 | 61.76037091 | -0.452105195 |
| homeostatic | 9dpa | 294.5444746 | 338.9684275 | 316.756451 | 0.19932056 |
| homeostatic | 9dpa | 232.353738 | 134.1651169 | 183.2594275 | -0.791233418 |
| homeostatic | 9dpa | 462.5897796 | 591.9848572 | 527.2873184 | 0.355383462 |
| homeostatic | 9dpa | 19.37894058 | 39.13525 | 29.25709529 | 1.012646953 |
| homeostatic | 9dpa | 86.0891724 | 39.19696881 | 62.64307061 | -1.135913348 |
| homeostatic | 9dpa | 217.6968599 | 257.406768 | 237.551814 | 0.240910467 |
| homeostatic | 9dpa | 163.0218782 | 141.9208303 | 152.4713542 | -0.197153581 |

| | | | | | |
|---|---|---|---|---|---|
| homeostatic | 9dpa | 48.28546112 | 100.6405711 | 74.46301611 | 1.060055872 |
| homeostatic | 9dpa | 154.6874932 | 145.3313361 | 150.0094147 | -0.090449681 |
| homeostatic | 9dpa | 113.4637138 | 53.84006327 | 83.65188853 | -1.074499995 |
| homeostatic | 9dpa | 46.43438492 | 22.06698696 | 34.25068594 | -1.075839439 |
| homeostatic | 9dpa | 182.0946453 | 157.8013386 | 169.947992 | -0.211762543 |
| homeostatic | 9dpa | 71.66983016 | 26.64994679 | 49.15988847 | -1.427724519 |
| homeostatic | 9dpa | 67.77861188 | 47.82185192 | 57.8002319 | -0.501894045 |
| homeostatic | 9dpa | 21.24110753 | 43.12629238 | 32.18369995 | 1.023653503 |
| homeostatic | 9dpa | 133.5541057 | 146.0985322 | 139.8263189 | 0.127167495 |
| homeostatic | 9dpa | 2526.917921 | 2452.080428 | 2489.499175 | -0.041909165 |
| homeostatic | 9dpa | 129.7259028 | 138.6944761 | 134.2101894 | 0.092927426 |
| homeostatic | 9dpa | 2321.303616 | 1858.897868 | 2090.100742 | -0.320692007 |
| homeostatic | 9dpa | 29.33227212 | 18.97481732 | 24.15354472 | -0.639664098 |
| homeostatic | 9dpa | 4088.815301 | 4234.175565 | 4161.495433 | 0.050807722 |
| homeostatic | 9dpa | 61.61710792 | 52.60744977 | 57.11227885 | -0.225860392 |
| homeostatic | 9dpa | 39.43807612 | 33.35831546 | 36.39819579 | -0.242699281 |
| homeostatic | 9dpa | 357.3985263 | 402.4368758 | 379.917701 | 0.16910459 |
| homeostatic | 9dpa | 17.64767447 | 28.99809402 | 23.32288425 | 0.715481419 |
| homeostatic | 9dpa | 1142.081682 | 1034.266895 | 1088.174289 | -0.144235432 |
| homeostatic | 9dpa | 11.92537606 | 39.83428273 | 25.87982939 | 1.741469148 |
| homeostatic | 9dpa | 53.98896609 | 37.39637701 | 45.69267155 | -0.52789792 |
| homeostatic | 9dpa | 81.19225132 | 93.51542353 | 87.35383743 | 0.20079049 |
| homeostatic | 9dpa | 122.7375342 | 133.0853921 | 127.9114631 | 0.122156752 |
| homeostatic | 9dpa | 65.26358077 | 48.51840182 | 56.89099129 | -0.428651738 |
| homeostatic | 9dpa | 6211.331668 | 6594.405596 | 6402.868632 | 0.086478588 |
| homeostatic | 9dpa | 100.6690732 | 116.4513655 | 108.5602193 | 0.215998354 |
| homeostatic | 9dpa | 200.2421944 | 156.6828035 | 178.462499 | -0.356005534 |
| homeostatic | 9dpa | 113.547076 | 139.7075084 | 126.6272922 | 0.303680395 |
| homeostatic | 9dpa | 307.4195253 | 360.7459874 | 334.0827564 | 0.231441843 |
| homeostatic | 9dpa | 218.2089928 | 126.8602926 | 172.5346427 | -0.783479012 |
| homeostatic | 9dpa | 101.463416 | 29.75542043 | 65.6094182 | -1.769277086 |
| homeostatic | 9dpa | 28.92482398 | 24.88469487 | 26.90475943 | -0.209207186 |
| homeostatic | 9dpa | 188.6052041 | 169.5477863 | 179.0764952 | -0.147273347 |
| homeostatic | 9dpa | 28.4538897 | 16.80937368 | 22.63163169 | -0.760221577 |
| homeostatic | 9dpa | 64.89940466 | 54.46974744 | 59.68457605 | -0.26397764 |
| homeostatic | 9dpa | 79.04587482 | 65.32742341 | 72.18664911 | -0.266538221 |
| homeostatic | 9dpa | 80.66094979 | 23.87622259 | 52.26858619 | -1.753588541 |
| homeostatic | 9dpa | 108.7468054 | 62.61150192 | 85.67915365 | -0.797307956 |
| homeostatic | 9dpa | 1531.171314 | 1719.378281 | 1625.274798 | 0.167984431 |
| homeostatic | 9dpa | 73.68873209 | 86.83374614 | 80.26123912 | 0.238177941 |
| homeostatic | 9dpa | 65.53200192 | 99.12250524 | 82.32725358 | 0.598492114 |
| homeostatic | 9dpa | 7602.78451 | 7068.762652 | 7335.773581 | -0.105157471 |
| homeostatic | 9dpa | 10.59846122 | 47.72083368 | 29.15964745 | 2.169230442 |
| homeostatic | 9dpa | 886.895025 | 928.6128848 | 907.7539549 | 0.068478549 |
| homeostatic | 9dpa | 53.2866694 | 20.51384565 | 36.90025752 | -1.374345057 |

| | | | | | |
|---|---|---|---|---|---|
| homeostatic | 9dpa | 94.01790454 | 72.25764231 | 83.13777342 | -0.379262946 |
| homeostatic | 9dpa | 85.47048916 | 97.35307981 | 91.41178449 | 0.186109451 |
| homeostatic | 9dpa | 97.49085642 | 111.7956893 | 104.6432728 | 0.193248941 |
| homeostatic | 9dpa | 34.0330546 | 16.66826464 | 25.35065962 | -1.029521798 |
| homeostatic | 9dpa | 33.95197931 | 7.513496619 | 20.73273796 | -2.170202134 |
| homeostatic | 9dpa | 392.2670059 | 375.8456085 | 384.0563072 | -0.060979966 |
| homeostatic | 9dpa | 67.25490856 | 56.79968149 | 62.02729503 | -0.249737983 |
| homeostatic | 9dpa | 35.00143819 | 29.15618772 | 32.07881296 | -0.271869724 |
| homeostatic | 9dpa | 96.6653028 | 79.08506632 | 87.87518456 | -0.284900756 |
| homeostatic | 9dpa | 67.02141574 | 59.73005102 | 63.37573338 | -0.153633931 |
| homeostatic | 9dpa | 25.61776871 | 37.76953024 | 31.69364948 | 0.565204007 |
| homeostatic | 9dpa | 17.6299508 | 44.91462353 | 31.27228716 | 1.348481234 |
| homeostatic | 9dpa | 64.10975931 | 78.67231728 | 71.39103829 | 0.300513145 |
| homeostatic | 9dpa | 88.0607822 | 99.20970936 | 93.63524578 | 0.169980957 |
| homeostatic | 9dpa | 55.0462822 | 72.92517373 | 63.98572796 | 0.402968423 |
| homeostatic | 9dpa | 6411.774897 | 7155.893568 | 6783.834232 | 0.158444659 |
| homeostatic | 9dpa | 55.9990298 | 65.90779837 | 60.95341408 | 0.243222526 |
| homeostatic | 9dpa | 13.60047601 | 28.18325669 | 20.89186635 | 1.052815229 |
| homeostatic | 9dpa | 125.8020466 | 152.5315864 | 139.1668165 | 0.279445126 |
| homeostatic | 9dpa | 237.8875728 | 222.0270016 | 229.9572872 | -0.104300364 |
| homeostatic | 9dpa | 77.27484476 | 94.62450888 | 85.94967682 | 0.29246139 |
| homeostatic | 9dpa | 486.9685776 | 438.3331098 | 462.6508437 | -0.155006413 |
| homeostatic | 9dpa | 38.94180643 | 34.39790666 | 36.66985655 | -0.181571216 |
| homeostatic | 9dpa | 52.90161293 | 30.77991321 | 41.84076307 | -0.782749736 |
| homeostatic | 9dpa | 200.9152172 | 224.3165779 | 212.6158975 | 0.157465158 |
| homeostatic | 9dpa | 12.57971775 | 32.95927313 | 22.76949544 | 1.388740915 |
| homeostatic | 9dpa | 14.20644802 | 37.41411743 | 25.81028273 | 1.394505976 |
| homeostatic | 9dpa | 80.04806676 | 70.21088263 | 75.12947469 | -0.195389627 |
| homeostatic | 9dpa | 207.5154028 | 182.0997092 | 194.807556 | -0.190828664 |
| homeostatic | 9dpa | 138.05199 | 129.3078871 | 133.6799385 | -0.105887214 |
| homeostatic | 9dpa | 94.07088541 | 78.83616689 | 86.45352615 | -0.248795819 |
| homeostatic | 9dpa | 39.68785478 | 177.4961663 | 108.5920106 | 2.160403589 |
| homeostatic | 9dpa | 47.27758079 | 10.51889527 | 28.89823803 | -2.164434706 |
| homeostatic | 9dpa | 60.8642787 | 55.81632948 | 58.34030409 | -0.1405303 |
| homeostatic | 9dpa | 59.75995174 | 67.12646272 | 63.44320723 | 0.172130013 |
| homeostatic | 9dpa | 195.8877769 | 61.43896722 | 128.6633721 | -1.672277256 |
| homeostatic | 9dpa | 981.3317972 | 812.4938807 | 896.912839 | -0.271605224 |
| homeostatic | 9dpa | 90.80706268 | 35.02982453 | 62.91844361 | -1.374433663 |
| homeostatic | 9dpa | 36526.20224 | 39489.01701 | 38007.60962 | 0.112529727 |
| homeostatic | 9dpa | 6.495781155 | 29.16952863 | 17.83265489 | 2.167441276 |
| homeostatic | 9dpa | 121.9577302 | 137.6211623 | 129.7894463 | 0.165751429 |
| homeostatic | 9dpa | 16.91739394 | 75.60375951 | 46.26057673 | 2.160893434 |
| homeostatic | 9dpa | 119.5257715 | 95.19033529 | 107.3580534 | -0.329953349 |
| homeostatic | 9dpa | 1849.097844 | 1657.759843 | 1753.428843 | -0.157749747 |
| homeostatic | 9dpa | 41.96301016 | 27.69750508 | 34.83025762 | -0.602597827 |

| | | | | | |
|---|---|---|---|---|---|
| homeostatic | 9dpa | 141.9941728 | 132.8791428 | 137.4366578 | -0.092415717 |
| homeostatic | 9dpa | 42.83670287 | 26.6906086 | 34.76365573 | -0.679634032 |
| homeostatic | 9dpa | 36.01302641 | 8.032209262 | 22.02261784 | -2.16413366 |
| homeostatic | 9dpa | 28.63692794 | 13.254206 | 20.94556697 | -1.108982792 |
| homeostatic | 9dpa | 20560.18256 | 22281.64019 | 21420.91138 | 0.116010506 |
| homeostatic | 9dpa | 297.8168426 | 180.6219005 | 239.2193715 | -0.721092287 |
| homeostatic | 9dpa | 67.92838122 | 56.56456966 | 62.24647544 | -0.265433031 |
| homeostatic | 9dpa | 47.19869328 | 39.9535534 | 43.57612334 | -0.230361678 |
| homeostatic | 9dpa | 105.595413 | 85.56531696 | 95.58036497 | -0.300565276 |
| homeostatic | 9dpa | 26.98017388 | 17.99214218 | 22.48615803 | -0.578416474 |
| homeostatic | 9dpa | 122.0793885 | 108.2713923 | 115.1753904 | -0.170485838 |
| homeostatic | 9dpa | 29.05635138 | 8.68226276 | 18.86930707 | -1.735421571 |
| homeostatic | 9dpa | 68.83001615 | 61.11141499 | 64.97071557 | -0.182950911 |
| homeostatic | 9dpa | 117.2379833 | 104.9481938 | 111.0930885 | -0.154782195 |
| homeostatic | 9dpa | 32.61257744 | 28.76194707 | 30.68726226 | -0.1966537 |
| homeostatic | 9dpa | 32.13278439 | 41.03417504 | 36.58347971 | 0.356687429 |
| homeostatic | 9dpa | 91.57204474 | 53.85516969 | 72.71360721 | -0.766819114 |
| homeostatic | 9dpa | 136.5139084 | 106.7183901 | 121.6161493 | -0.354036379 |
| homeostatic | 9dpa | 751.573901 | 609.6078719 | 680.5908864 | -0.303020187 |
| homeostatic | 9dpa | 58.75518078 | 46.17228095 | 52.46373086 | -0.359319253 |
| homeostatic | 9dpa | 85.80424818 | 40.19794722 | 63.0010977 | -1.094541922 |
| homeostatic | 9dpa | 703.1791143 | 670.8884722 | 687.0337932 | -0.067791115 |
| homeostatic | 9dpa | 200.4127252 | 276.5443354 | 238.4785303 | 0.465426313 |
| homeostatic | 9dpa | 57.50417846 | 51.4774707 | 54.49082458 | -0.158824289 |
| homeostatic | 9dpa | 15.02354008 | 66.94528861 | 40.98441434 | 2.156247837 |
| homeostatic | 9dpa | 519.2129031 | 565.4386187 | 542.3257609 | 0.11962959 |
| homeostatic | 9dpa | 29.9057848 | 39.64432632 | 34.77505556 | 0.413141386 |
| homeostatic | 9dpa | 1666.511219 | 1809.498721 | 1738.00497 | 0.118751638 |
| homeostatic | 9dpa | 13.25139356 | 44.85559061 | 29.05349208 | 1.758881248 |
| homeostatic | 9dpa | 36.04078661 | 53.75686039 | 44.8988235 | 0.569740838 |
| homeostatic | 9dpa | 419.7482786 | 394.8329992 | 407.2906389 | -0.087976433 |
| homeostatic | 9dpa | 54.59840038 | 26.56689325 | 40.58264682 | -1.035085121 |
| homeostatic | 9dpa | 89.92377706 | 75.8420899 | 82.88293348 | -0.244855962 |
| homeostatic | 9dpa | 122.4467978 | 138.3672832 | 130.4070405 | 0.178563613 |
| homeostatic | 9dpa | 195.8394697 | 228.762168 | 212.3008188 | 0.221035609 |
| homeostatic | 9dpa | 27.69521127 | 32.06401402 | 29.87961264 | 0.20404455 |
| homeostatic | 9dpa | 36.45927511 | 46.73398242 | 41.59662877 | 0.353667096 |
| homeostatic | 9dpa | 50.51769854 | 15.06779774 | 32.79274814 | -1.744491117 |
| homeostatic | 9dpa | 18.91853195 | 62.4274457 | 40.67298883 | 1.723088391 |
| homeostatic | 9dpa | 33.94347883 | 7.614270513 | 20.77887467 | -2.157682891 |
| homeostatic | 9dpa | 78.90423872 | 65.69213704 | 72.29818788 | -0.265046598 |
| homeostatic | 9dpa | 470.3546266 | 429.8563631 | 450.1054949 | -0.127282484 |
| homeostatic | 9dpa | 3594.77462 | 3724.33132 | 3659.55297 | 0.050528894 |
| homeostatic | 9dpa | 452.9319049 | 369.502259 | 411.2170819 | -0.295454224 |
| homeostatic | 9dpa | 128.2701869 | 110.1764748 | 119.2233308 | -0.223637273 |

| | | | | | |
|---|---|---|---|---|---|
| homeostatic | 9dpa | 23.94971474 | 61.39202545 | 42.6708701 | 1.358899036 |
| homeostatic | 9dpa | 450.6644954 | 411.8652629 | 431.2648791 | -0.132544132 |
| homeostatic | 9dpa | 29.771447 | 36.26286115 | 33.01715407 | 0.272064783 |
| homeostatic | 9dpa | 49.77406596 | 35.89452882 | 42.83429739 | -0.46502587 |
| homeostatic | 9dpa | 166.3284815 | 52.08025156 | 109.2043665 | -1.675883748 |
| homeostatic | 9dpa | 8696.300905 | 8207.249782 | 8451.775344 | -0.083288459 |
| homeostatic | 9dpa | 53.25791273 | 45.45411504 | 49.35601389 | -0.225660537 |
| homeostatic | 9dpa | 31.88511666 | 9.310958854 | 20.59803776 | -1.776584044 |
| homeostatic | 9dpa | 45.73987348 | 18.21363668 | 31.97675508 | -1.326130986 |
| homeostatic | 9dpa | 26.66995545 | 19.389041 | 23.02949822 | -0.447822884 |
| homeostatic | 9dpa | 1254.587336 | 1320.433727 | 1287.510532 | 0.075534108 |
| homeostatic | 9dpa | 28.95852158 | 35.69640011 | 32.32746084 | 0.311236052 |
| homeostatic | 9dpa | 27.4910984 | 32.91043552 | 30.20076696 | 0.263489266 |
| homeostatic | 9dpa | 76.37912734 | 106.4312487 | 91.40518802 | 0.480320324 |
| homeostatic | 9dpa | 155.2926832 | 173.6329407 | 164.4628119 | 0.164385324 |
| homeostatic | 9dpa | 71.62885856 | 54.43055197 | 63.02970526 | -0.389866559 |
| homeostatic | 9dpa | 80.36318044 | 73.57903249 | 76.97110646 | -0.116750331 |
| homeostatic | 9dpa | 3337.298155 | 4817.052921 | 4077.175538 | 0.529461407 |
| homeostatic | 9dpa | 30.73000666 | 45.1307594 | 37.93038303 | 0.550476328 |
| homeostatic | 9dpa | 139.6577587 | 124.1480107 | 131.9028847 | -0.169618758 |
| homeostatic | 9dpa | 71.66995401 | 57.69765083 | 64.68380242 | -0.310147717 |
| homeostatic | 9dpa | 44.65005387 | 34.58964867 | 39.61985127 | -0.371731007 |
| homeostatic | 9dpa | 32.02088283 | 141.9000958 | 86.96048932 | 2.147133009 |
| homeostatic | 9dpa | 132.4851944 | 94.79326229 | 113.6392283 | -0.479143114 |
| homeostatic | 9dpa | 35.76832121 | 8.014396394 | 21.8913588 | -2.152611209 |
| homeostatic | 9dpa | 49.05152604 | 11.01979504 | 30.03566054 | -2.15025031 |
| homeostatic | 9dpa | 43.7429929 | 30.48114399 | 37.11206845 | -0.527013802 |
| homeostatic | 9dpa | 607.942618 | 568.5393046 | 588.2409613 | -0.097747401 |
| homeostatic | 9dpa | 25.4782363 | 41.22384755 | 33.35104192 | 0.69027961 |
| homeostatic | 9dpa | 510.2014638 | 455.900517 | 483.0509904 | -0.162479823 |
| homeostatic | 9dpa | 828.2224651 | 755.5062097 | 791.8643374 | -0.13109573 |
| homeostatic | 9dpa | 1079.451248 | 1225.48646 | 1152.468854 | 0.183396305 |
| homeostatic | 9dpa | 66.1569725 | 109.378168 | 87.76757026 | 0.726707578 |
| homeostatic | 9dpa | 280.1341922 | 253.0963751 | 266.6152837 | -0.142005341 |
| homeostatic | 9dpa | 73.49591326 | 63.75714781 | 68.62653054 | -0.197642268 |
| homeostatic | 9dpa | 19.28133709 | 48.47516485 | 33.87825097 | 1.329900349 |
| homeostatic | 9dpa | 189.2397754 | 198.100156 | 193.6699657 | 0.069566622 |
| homeostatic | 9dpa | 66.87146867 | 60.39728494 | 63.6343768 | -0.146214684 |
| homeostatic | 9dpa | 58.81543587 | 45.3400908 | 52.07776333 | -0.375735155 |
| homeostatic | 9dpa | 161.8906241 | 76.24574274 | 119.0681834 | -1.085093908 |
| homeostatic | 9dpa | 28.43047394 | 11.07303459 | 19.75175427 | -1.365135787 |
| homeostatic | 9dpa | 61.5947862 | 18.42683301 | 40.01080961 | -1.740585223 |
| homeostatic | 9dpa | 43.4126591 | 13.19036073 | 28.30150991 | -1.713704726 |
| homeostatic | 9dpa | 38.40016955 | 46.86888203 | 42.63452579 | 0.282954202 |
| homeostatic | 9dpa | 686.1396741 | 747.4454635 | 716.7925688 | 0.123875093 |

| | | | | | |
|---|---|---|---|---|---|
| homeostatic | 9dpa | 78.96885725 | 30.59588375 | 54.7823705 | -1.367239293 |
| homeostatic | 9dpa | 28.30728023 | 36.23707007 | 32.27217515 | 0.364268768 |
| homeostatic | 9dpa | 165.360703 | 129.7714085 | 147.5660557 | -0.349881794 |
| homeostatic | 9dpa | 39.87146919 | 34.24898676 | 37.06022797 | -0.212220864 |
| homeostatic | 9dpa | 170.4900549 | 153.8556982 | 162.1728765 | -0.148209078 |
| homeostatic | 9dpa | 16.0133831 | 4.410454194 | 10.21191865 | -1.861474149 |
| homeostatic | 9dpa | 42.68691187 | 33.48353403 | 38.08522295 | -0.338045215 |
| homeostatic | 9dpa | 121.2906392 | 161.133108 | 141.2118736 | 0.410472918 |
| homeostatic | 9dpa | 614.1417988 | 576.3600007 | 595.2508998 | -0.093937676 |
| homeostatic | 9dpa | 226.4343805 | 215.2083357 | 220.8213581 | -0.080879623 |
| homeostatic | 9dpa | 227.3836913 | 208.6533025 | 218.0184969 | -0.131348712 |
| homeostatic | 9dpa | 31.66716601 | 26.69002057 | 29.17859329 | -0.237065557 |
| homeostatic | 9dpa | 59.85687396 | 53.64305932 | 56.74996664 | -0.159535521 |
| homeostatic | 9dpa | 57.60147646 | 38.98609596 | 48.29378621 | -0.555947397 |
| homeostatic | 9dpa | 300.0022603 | 177.2281608 | 238.6152106 | -0.759950733 |
| homeostatic | 9dpa | 233.3176406 | 295.0572519 | 264.1874462 | 0.338305722 |
| homeostatic | 9dpa | 85.9789789 | 74.19679313 | 80.08788602 | -0.220361989 |
| homeostatic | 9dpa | 127.6550542 | 103.5814437 | 115.6182489 | -0.29508926 |
| homeostatic | 9dpa | 63.29116235 | 39.1640788 | 51.22762058 | -0.690755701 |
| homeostatic | 9dpa | 106.9834192 | 154.0764125 | 130.5299158 | 0.525517173 |
| homeostatic | 9dpa | 39.00890092 | 33.20270006 | 36.10580049 | -0.242126858 |
| homeostatic | 9dpa | 56.47553012 | 67.86968764 | 62.17260888 | 0.260601069 |
| homeostatic | 9dpa | 91.83057281 | 80.87127809 | 86.35092545 | -0.180955932 |
| homeostatic | 9dpa | 164.4587628 | 181.0265168 | 172.7426398 | 0.139376925 |
| homeostatic | 9dpa | 11.29047676 | 28.65743281 | 19.97395479 | 1.342547683 |
| homeostatic | 9dpa | 69.40860463 | 96.10138298 | 82.7549938 | 0.474373422 |
| homeostatic | 9dpa | 1126.446541 | 1176.815851 | 1151.631196 | 0.064482811 |
| homeostatic | 9dpa | 33.01308641 | 20.36205817 | 26.68757229 | -0.69485454 |
| homeostatic | 9dpa | 43.59950267 | 48.12654891 | 45.86302579 | 0.155400574 |
| homeostatic | 9dpa | 59.65928093 | 53.85767358 | 56.75847725 | -0.138446245 |
| homeostatic | 9dpa | 42.28414909 | 25.09302385 | 33.68858647 | -0.748729149 |
| homeostatic | 9dpa | 134.9349832 | 147.0042553 | 140.9696192 | 0.120961755 |
| homeostatic | 9dpa | 26.02402757 | 20.49752062 | 23.2607741 | -0.332985322 |
| homeostatic | 9dpa | 30.81137102 | 67.46841239 | 49.1398917 | 1.133289655 |
| homeostatic | 9dpa | 53.70162832 | 26.52513237 | 40.11338035 | -1.018395764 |
| homeostatic | 9dpa | 137.4869165 | 53.09537611 | 95.2911463 | -1.370625826 |
| homeostatic | 9dpa | 50.6118418 | 59.61314149 | 55.11249164 | 0.244745043 |
| homeostatic | 9dpa | 27.52143498 | 13.29645843 | 20.40894671 | -1.046046732 |
| homeostatic | 9dpa | 102.9436376 | 140.9225009 | 121.9330693 | 0.454572842 |
| homeostatic | 9dpa | 33.85010456 | 44.40097558 | 39.12554007 | 0.380979882 |
| homeostatic | 9dpa | 51.7130789 | 43.18929597 | 47.45118744 | -0.256159204 |
| homeostatic | 9dpa | 192.7743282 | 174.8501732 | 183.8122507 | -0.142945562 |
| homeostatic | 9dpa | 50.34267937 | 11.42140577 | 30.88204257 | -2.14067707 |
| homeostatic | 9dpa | 32.90180814 | 67.58469979 | 50.24325396 | 1.038506896 |
| homeostatic | 9dpa | 169.6062493 | 156.1474377 | 162.8768435 | -0.114505554 |

| | | | | | |
|---|---|---|---|---|---|
| homeostatic | 9dpa | 39.7586952 | 47.22743077 | 43.49306299 | 0.255503899 |
| homeostatic | 9dpa | 123.3349308 | 205.8960741 | 164.6155025 | 0.739836829 |
| homeostatic | 9dpa | 93.19248003 | 101.1005386 | 97.14650933 | 0.129525611 |
| homeostatic | 9dpa | 27.99990716 | 57.36766708 | 42.68378712 | 1.035215691 |
| homeostatic | 9dpa | 2757.715471 | 2921.688874 | 2839.702172 | 0.08348004 |
| homeostatic | 9dpa | 61.55138369 | 47.86538777 | 54.70838573 | -0.35796489 |
| homeostatic | 9dpa | 50.32679159 | 55.58604611 | 52.95641885 | 0.13482885 |
| homeostatic | 9dpa | 110.1820389 | 51.89125038 | 81.03664464 | -1.085090452 |
| homeostatic | 9dpa | 45.40148009 | 27.24336505 | 36.32242257 | -0.733208576 |
| homeostatic | 9dpa | 904.0839971 | 844.0786745 | 874.0813358 | -0.098682302 |
| homeostatic | 9dpa | 99.64355713 | 120.8318304 | 110.2376938 | 0.275090074 |
| homeostatic | 9dpa | 314.6742918 | 335.3343343 | 325.0043131 | 0.093525902 |
| homeostatic | 9dpa | 69.34926113 | 124.2758315 | 96.81254632 | 0.840867065 |
| homeostatic | 9dpa | 118.3118899 | 56.62781542 | 87.46985268 | -1.063127352 |
| homeostatic | 9dpa | 218.6306315 | 128.7492217 | 173.6899266 | -0.763964274 |
| homeostatic | 9dpa | 32.32050863 | 83.12288016 | 57.72169439 | 1.36135351 |
| homeostatic | 9dpa | 28.52969107 | 23.45325076 | 25.99147092 | -0.278406254 |
| homeostatic | 9dpa | 21.28282609 | 44.12859947 | 32.70571278 | 1.05263535 |
| homeostatic | 9dpa | 56.42743266 | 44.23124309 | 50.32933788 | -0.356037886 |
| homeostatic | 9dpa | 15.83893949 | 26.18458236 | 21.01176092 | 0.727555024 |
| homeostatic | 9dpa | 69.25634014 | 143.4120689 | 106.3342045 | 1.049782256 |
| homeostatic | 9dpa | 67.07580968 | 20.06663847 | 43.57122408 | -1.741408415 |
| homeostatic | 9dpa | 30.60972837 | 50.30010085 | 40.45491461 | 0.718661074 |
| homeostatic | 9dpa | 432.7174138 | 452.4731428 | 442.5952783 | 0.064159371 |
| homeostatic | 9dpa | 7.215973596 | 31.84712534 | 19.53154947 | 2.138835066 |
| homeostatic | 9dpa | 143.6664213 | 107.9574177 | 125.8119195 | -0.411781886 |
| homeostatic | 9dpa | 21.24525862 | 43.25521408 | 32.25023635 | 1.025812811 |
| homeostatic | 9dpa | 316.0355685 | 262.2151892 | 289.1253789 | -0.268290265 |
| homeostatic | 9dpa | 37.98105601 | 23.09578004 | 30.53841803 | -0.70864455 |
| homeostatic | 9dpa | 156.5215285 | 190.0489442 | 173.2852364 | 0.278907388 |
| homeostatic | 9dpa | 190.0043503 | 158.7548148 | 174.3795826 | -0.259839709 |
| homeostatic | 9dpa | 1952.774719 | 2029.711564 | 1991.243142 | 0.05622792 |
| homeostatic | 9dpa | 285.0989752 | 271.2355337 | 278.1672545 | -0.071492807 |
| homeostatic | 9dpa | 46.98348989 | 38.78797297 | 42.88573143 | -0.274585618 |
| homeostatic | 9dpa | 94.27294822 | 85.22875868 | 89.75085345 | -0.143814143 |
| homeostatic | 9dpa | 85.99483549 | 79.63056074 | 82.81269812 | -0.125956112 |
| homeostatic | 9dpa | 5143.073979 | 4353.354661 | 4748.21432 | -0.240487782 |
| homeostatic | 9dpa | 95.52478505 | 85.9120524 | 90.71841873 | -0.154651977 |
| homeostatic | 9dpa | 50.92650528 | 59.89737846 | 55.41194187 | 0.228179743 |
| homeostatic | 9dpa | 14.69871933 | 64.38340658 | 39.54106296 | 2.132103498 |
| homeostatic | 9dpa | 85.99831128 | 32.09389836 | 59.04610482 | -1.423987337 |
| homeostatic | 9dpa | 152215.8443 | 160350.8362 | 156283.3403 | 0.075123913 |
| homeostatic | 9dpa | 53.56070023 | 12.18856118 | 32.87463071 | -2.13200392 |
| homeostatic | 9dpa | 11.17274359 | 36.26776962 | 23.7202566 | 1.699041159 |
| homeostatic | 9dpa | 55.27624367 | 62.57152633 | 58.923885 | 0.191039009 |

| | | | | | |
|---|---|---|---|---|---|
| homeostatic | 9dpa | 910.8315039 | 991.638723 | 951.2351135 | 0.121933999 |
| homeostatic | 9dpa | 119.4042062 | 158.3935951 | 138.8989007 | 0.410002864 |
| homeostatic | 9dpa | 67.60713291 | 56.60170034 | 62.10441662 | -0.259325933 |
| homeostatic | 9dpa | 40.80300879 | 92.46585882 | 66.63443381 | 1.179274031 |
| homeostatic | 9dpa | 46.5316194 | 78.48858533 | 62.51010237 | 0.751926657 |
| homeostatic | 9dpa | 57.67368615 | 44.65927451 | 51.16648033 | -0.372835385 |
| homeostatic | 9dpa | 27.9141232 | 34.31141279 | 31.112768 | 0.291732105 |
| homeostatic | 9dpa | 64.84001705 | 19.86902439 | 42.35452072 | -1.702305185 |
| homeostatic | 9dpa | 50.3557612 | 23.56573558 | 36.96074839 | -1.09741513 |
| homeostatic | 9dpa | 49.15448286 | 101.5102305 | 75.33235667 | 1.046173425 |
| homeostatic | 9dpa | 167.5900166 | 157.4125046 | 162.5012606 | -0.08724674 |
| homeostatic | 9dpa | 24.71001582 | 49.54445759 | 37.12723671 | 1.006068558 |
| homeostatic | 9dpa | 13.15452762 | 33.07015102 | 23.11233932 | 1.331470995 |
| homeostatic | 9dpa | 85.48324736 | 65.22309097 | 75.35316916 | -0.387142904 |
| homeostatic | 9dpa | 95.44924384 | 72.47764898 | 83.96344641 | -0.397849551 |
| homeostatic | 9dpa | 335.6726876 | 309.1193567 | 322.3960221 | -0.12062642 |
| homeostatic | 9dpa | 113.9484125 | 136.5158539 | 125.2321332 | 0.257401284 |
| homeostatic | 9dpa | 35.18255935 | 8.032209262 | 21.60738431 | -2.130605993 |
| homeostatic | 9dpa | 255.5905746 | 275.6201667 | 265.6053706 | 0.109086541 |
| homeostatic | 9dpa | 158.2059528 | 131.0087126 | 144.6073327 | -0.274844767 |
| homeostatic | 9dpa | 308.395169 | 350.4848533 | 329.4400112 | 0.184408098 |
| homeostatic | 9dpa | 56.77689565 | 49.04133176 | 52.9091137 | -0.202184119 |
| homeostatic | 9dpa | 11.17274359 | 37.24062681 | 24.2066852 | 1.736128473 |
| homeostatic | 9dpa | 35.41861378 | 95.74071655 | 65.57966516 | 1.434473398 |
| homeostatic | 9dpa | 166.4866313 | 121.7392295 | 144.1129304 | -0.451429231 |
| homeostatic | 9dpa | 233.4010897 | 260.9045097 | 247.1527997 | 0.163274102 |
| homeostatic | 9dpa | 51.01445993 | 61.30100813 | 56.15773403 | 0.259278848 |
| homeostatic | 9dpa | 28.63449484 | 6.51169707 | 17.57309596 | -2.13056013 |
| homeostatic | 9dpa | 953.7541924 | 918.7287647 | 936.2414785 | -0.054376128 |
| homeostatic | 9dpa | 41.04201345 | 12.28455534 | 26.6632844 | -1.739693877 |
| homeostatic | 9dpa | 74.24481611 | 47.21886682 | 60.73184146 | -0.652160458 |
| homeostatic | 9dpa | 245.2777302 | 225.6966291 | 235.4871797 | -0.121073165 |
| homeostatic | 9dpa | 27.89950034 | 6.344730478 | 17.12211541 | -2.130205392 |
| homeostatic | 9dpa | 32.64521994 | 12.40909493 | 22.52715743 | -1.398049371 |
| homeostatic | 9dpa | 354.8656962 | 340.2340258 | 347.549861 | -0.067632629 |
| homeostatic | 9dpa | 237.3586742 | 212.0437156 | 224.7011949 | -0.160988402 |
| homeostatic | 9dpa | 407.6763303 | 332.0076985 | 369.8420144 | -0.297029121 |
| homeostatic | 9dpa | 48.5804563 | 85.37527108 | 66.97786369 | 0.812726302 |
| homeostatic | 9dpa | 298.7460473 | 320.8549872 | 309.8005173 | 0.09815933 |
| homeostatic | 9dpa | 42.99054742 | 35.61432912 | 39.30243827 | -0.268911892 |
| homeostatic | 9dpa | 25.86602669 | 30.16454173 | 28.01528421 | 0.21173775 |
| homeostatic | 9dpa | 252.2498646 | 235.9969855 | 244.1234251 | -0.091968286 |
| homeostatic | 9dpa | 137.9673401 | 112.2636722 | 125.1155062 | -0.300262226 |
| homeostatic | 9dpa | 11.69240608 | 50.98004134 | 31.33622371 | 2.124678556 |
| homeostatic | 9dpa | 52.89651752 | 39.68830435 | 46.29241094 | -0.415567541 |

| | | | | | |
|---|---|---|---|---|---|
| homeostatic | 9dpa | 9.429367116 | 41.13000234 | 25.27968473 | 2.125919577 |
| homeostatic | 9dpa | 120.623204 | 127.9590122 | 124.2911081 | 0.089555192 |
| homeostatic | 9dpa | 24.80226869 | 51.10873722 | 37.95550296 | 1.041111396 |
| homeostatic | 9dpa | 37.68779832 | 33.23782472 | 35.46281152 | -0.173316282 |
| homeostatic | 9dpa | 104.5976554 | 67.59428805 | 86.09597175 | -0.630597651 |
| homeostatic | 9dpa | 35.36390712 | 10.46613909 | 22.9150231 | -1.756196775 |
| homeostatic | 9dpa | 161.9872831 | 208.4759402 | 185.2316117 | 0.361730524 |
| homeostatic | 9dpa | 80.31412854 | 39.66406493 | 59.98909674 | -1.019339513 |
| homeostatic | 9dpa | 25.38043517 | 18.06702403 | 21.7237296 | -0.49477001 |
| homeostatic | 9dpa | 43.2519521 | 9.922140854 | 26.58704647 | -2.123849067 |
| homeostatic | 9dpa | 61.66881681 | 28.61185677 | 45.14033679 | -1.109213063 |
| homeostatic | 9dpa | 171.2301313 | 82.4526594 | 126.8413953 | -1.053539255 |
| homeostatic | 9dpa | 138.6792222 | 126.1075131 | 132.3933676 | -0.138345958 |
| homeostatic | 9dpa | 26.71224767 | 55.45395635 | 41.08310201 | 1.054666313 |
| homeostatic | 9dpa | 2358.508653 | 2111.031869 | 2234.770261 | -0.159377997 |
| homeostatic | 9dpa | 62.97891295 | 52.43681441 | 57.70786368 | -0.26561209 |
| homeostatic | 9dpa | 8.05940608 | 27.30228555 | 17.68084581 | 1.759561211 |
| homeostatic | 9dpa | 24.93086272 | 5.676864112 | 15.30386341 | -2.127441767 |
| homeostatic | 9dpa | 157.3545483 | 116.8845039 | 137.1195261 | -0.425497454 |
| homeostatic | 9dpa | 398.4273865 | 494.7237389 | 446.5755627 | 0.313133434 |
| homeostatic | 9dpa | 12.99156231 | 42.00867944 | 27.50012088 | 1.693183345 |
| homeostatic | 9dpa | 42.59898783 | 53.53947911 | 48.06923347 | 0.334123395 |
| homeostatic | 9dpa | 30.19990897 | 12.10868232 | 21.15429564 | -1.315580167 |
| homeostatic | 9dpa | 211.3300305 | 255.7202227 | 233.5251266 | 0.27542521 |
| homeostatic | 9dpa | 92.71042221 | 108.4605805 | 100.5855014 | 0.232528967 |
| homeostatic | 9dpa | 98.24536233 | 107.8918772 | 103.0686198 | 0.126600469 |
| homeostatic | 9dpa | 15.71079695 | 32.4297307 | 24.07026383 | 1.044023745 |
| homeostatic | 9dpa | 50.8024565 | 42.14365613 | 46.47305632 | -0.267116663 |
| homeostatic | 9dpa | 13.8696701 | 34.68858335 | 24.27912672 | 1.320273256 |
| homeostatic | 9dpa | 388.6707462 | 414.5696607 | 401.6202034 | 0.096622753 |
| homeostatic | 9dpa | 136.2877791 | 150.6020858 | 143.4449324 | 0.145045581 |
| homeostatic | 9dpa | 49.1745127 | 42.19022224 | 45.68236747 | -0.225986347 |
| homeostatic | 9dpa | 171.217717 | 145.2890509 | 158.2533839 | -0.235980989 |
| homeostatic | 9dpa | 290.8735072 | 230.6588888 | 260.766198 | -0.335235426 |
| homeostatic | 9dpa | 35.01359607 | 8.014396394 | 21.51399623 | -2.121731782 |
| homeostatic | 9dpa | 7202.915465 | 7673.803192 | 7438.359328 | 0.091539781 |
| homeostatic | 9dpa | 330.2583332 | 283.0860186 | 306.6721759 | -0.221006981 |
| homeostatic | 9dpa | 414.5722911 | 355.3953832 | 384.9838371 | -0.221604075 |
| homeostatic | 9dpa | 679.2270805 | 627.3664449 | 653.2967627 | -0.114901686 |
| homeostatic | 9dpa | 17.94646623 | 28.96476315 | 23.45561469 | 0.693200427 |
| homeostatic | 9dpa | 17.36343646 | 75.39985008 | 46.38164327 | 2.117051219 |
| homeostatic | 9dpa | 1172.616082 | 1288.488329 | 1230.552205 | 0.135121268 |
| homeostatic | 9dpa | 89.90184647 | 80.49905289 | 85.20044968 | -0.156665648 |
| homeostatic | 9dpa | 20.32535744 | 42.09833455 | 31.211846 | 1.047648147 |
| homeostatic | 9dpa | 60.55737363 | 13.95949594 | 37.25843479 | -2.117429507 |

| | | | | | |
|---|---|---|---|---|---|
| homeostatic | 9dpa | 106.6125736 | 133.7315501 | 120.1720618 | 0.330057211 |
| homeostatic | 9dpa | 67.36372643 | 85.79137297 | 76.5775497 | 0.346203441 |
| homeostatic | 9dpa | 12.06397811 | 24.52184223 | 18.29291017 | 1.019706278 |
| homeostatic | 9dpa | 21.80017219 | 29.5591021 | 25.67963714 | 0.446747503 |
| homeostatic | 9dpa | 34.58847611 | 39.85019725 | 37.21933668 | 0.183388628 |
| homeostatic | 9dpa | 154.588784 | 91.45905058 | 123.0239173 | -0.755998871 |
| homeostatic | 9dpa | 33.61837249 | 10.08474087 | 21.85155668 | -1.742992368 |
| homeostatic | 9dpa | 46.24605289 | 10.65997872 | 28.4530158 | -2.117662231 |
| homeostatic | 9dpa | 37.81102218 | 28.23191465 | 33.02146842 | -0.416762718 |
| homeostatic | 9dpa | 32.42640208 | 26.41176193 | 29.419082 | -0.287283451 |
| homeostatic | 9dpa | 213.2537838 | 186.2169461 | 199.735365 | -0.198773627 |
| homeostatic | 9dpa | 123.2211151 | 171.9002191 | 147.5606671 | 0.478715121 |
| homeostatic | 9dpa | 150.7731288 | 213.5068646 | 182.1399967 | 0.500533718 |
| homeostatic | 9dpa | 10.46597714 | 25.97725826 | 18.2216177 | 1.314572954 |
| homeostatic | 9dpa | 280.9531618 | 166.9724997 | 223.9628308 | -0.750954072 |
| homeostatic | 9dpa | 75.37683032 | 130.6241127 | 103.0004715 | 0.793785933 |
| homeostatic | 9dpa | 1341.55691 | 1395.949976 | 1368.753443 | 0.058977389 |
| homeostatic | 9dpa | 36.68816375 | 22.3322186 | 29.51019118 | -0.719050162 |
| homeostatic | 9dpa | 341.9815764 | 285.1961503 | 313.5888633 | -0.259754805 |
| homeostatic | 9dpa | 61.91294746 | 55.33083217 | 58.62188981 | -0.167061254 |
| homeostatic | 9dpa | 82.70704012 | 73.97570884 | 78.34137448 | -0.165085359 |
| homeostatic | 9dpa | 130.1991506 | 118.7985109 | 124.4988307 | -0.127191419 |
| homeostatic | 9dpa | 180.222222 | 56.36267558 | 118.2924488 | -1.67698565 |
| homeostatic | 9dpa | 31.63873001 | 52.84663352 | 42.24268176 | 0.737475768 |
| homeostatic | 9dpa | 565.0380558 | 468.9410026 | 516.9895292 | -0.268572606 |
| homeostatic | 9dpa | 49.48958892 | 24.42230322 | 36.95594607 | -1.017554496 |
| homeostatic | 9dpa | 37.45567229 | 45.29677941 | 41.37622585 | 0.271674017 |
| homeostatic | 9dpa | 91.70800163 | 21.20475712 | 56.45637938 | -2.110597754 |
| homeostatic | 9dpa | 8.574431124 | 28.25755775 | 18.41599444 | 1.721363664 |
| homeostatic | 9dpa | 8.574431124 | 28.25755775 | 18.41599444 | 1.721363664 |
| homeostatic | 9dpa | 52.83540071 | 58.4728716 | 55.65413616 | 0.145552736 |
| homeostatic | 9dpa | 14.21758816 | 29.11231602 | 21.66495209 | 1.03738989 |
| homeostatic | 9dpa | 36.04476987 | 74.45412352 | 55.2494467 | 1.046164024 |
| homeostatic | 9dpa | 4888.840699 | 5293.185652 | 5091.013175 | 0.114733455 |
| homeostatic | 9dpa | 65.61945239 | 58.26225554 | 61.94085397 | -0.172884366 |
| homeostatic | 9dpa | 65.89092045 | 15.2799104 | 40.58541543 | -2.11072803 |
| homeostatic | 9dpa | 1953.728411 | 2022.864275 | 1988.296343 | 0.051340628 |
| homeostatic | 9dpa | 111.4468373 | 90.38445674 | 100.915647 | -0.299035104 |
| homeostatic | 9dpa | 15.81787927 | 26.70859545 | 21.26323736 | 0.751545592 |
| homeostatic | 9dpa | 36.31845856 | 59.87498784 | 48.0967232 | 0.721809642 |
| homeostatic | 9dpa | 27.82950662 | 69.77468654 | 48.80209658 | 1.326016426 |
| homeostatic | 9dpa | 60.84386502 | 29.90363448 | 45.37374975 | -1.023245382 |
| homeostatic | 9dpa | 30.73705394 | 50.25419436 | 40.49562415 | 0.712154844 |
| homeostatic | 9dpa | 4277.740835 | 3963.441438 | 4120.591137 | -0.110500099 |
| homeostatic | 9dpa | 38.56660244 | 98.78570789 | 68.67615516 | 1.356395707 |

| | | | | | |
|---|---|---|---|---|---|
| homeostatic | 9dpa | 102.4169748 | 90.52262214 | 96.46979848 | -0.168381452 |
| homeostatic | 9dpa | 69.92721178 | 27.12660987 | 48.52691083 | -1.365946769 |
| homeostatic | 9dpa | 39.28389542 | 32.34736165 | 35.81562853 | -0.274900351 |
| homeostatic | 9dpa | 103.1147131 | 61.80699324 | 82.46085318 | -0.738239175 |
| homeostatic | 9dpa | 37.59529118 | 44.92110032 | 41.25819575 | 0.259558482 |
| homeostatic | 9dpa | 129.1374055 | 154.7167058 | 141.9270556 | 0.263100358 |
| homeostatic | 9dpa | 66.63575794 | 80.19627348 | 73.41601571 | 0.265970602 |
| homeostatic | 9dpa | 35.91856859 | 18.36682002 | 27.1426943 | -0.96110097 |
| homeostatic | 9dpa | 30.57108195 | 26.34324725 | 28.4571646 | -0.208352572 |
| homeostatic | 9dpa | 1009.3993 | 1244.621089 | 1127.010195 | 0.302207461 |
| homeostatic | 9dpa | 47.23660874 | 38.01293512 | 42.62477193 | -0.304815925 |
| homeostatic | 9dpa | 49.0425607 | 211.1281059 | 130.0853333 | 2.105568403 |
| homeostatic | 9dpa | 14.74532637 | 47.36285997 | 31.05409317 | 1.684968656 |
| homeostatic | 9dpa | 694.1566052 | 739.7611062 | 716.9588557 | 0.08901076 |
| homeostatic | 9dpa | 100.1619964 | 83.86976821 | 92.01588232 | -0.258260021 |
| homeostatic | 9dpa | 207.6085831 | 182.5817089 | 195.095146 | -0.189799726 |
| homeostatic | 9dpa | 10.51403173 | 19.15778457 | 14.83590815 | 0.851761529 |
| homeostatic | 9dpa | 170.6401924 | 114.1026494 | 142.3714209 | -0.581601144 |
| homeostatic | 9dpa | 27721.50145 | 26229.26825 | 26975.38485 | -0.079786565 |
| homeostatic | 9dpa | 83.04626863 | 37.83485668 | 60.44056265 | -1.134161301 |
| homeostatic | 9dpa | 64.15370437 | 54.96556587 | 59.55963512 | -0.209664625 |
| homeostatic | 9dpa | 289.6713835 | 324.5142974 | 307.0928405 | 0.165486573 |
| homeostatic | 9dpa | 57.65216567 | 94.93853804 | 76.29535185 | 0.721227603 |
| homeostatic | 9dpa | 39.34783658 | 34.2011078 | 36.77447219 | -0.191468334 |
| homeostatic | 9dpa | 177.6442194 | 169.9127953 | 173.7785073 | -0.071782183 |
| homeostatic | 9dpa | 89.26319329 | 52.74710265 | 71.00514797 | -0.759452697 |
| homeostatic | 9dpa | 89.64560516 | 44.18467162 | 66.91513839 | -1.01917855 |
| homeostatic | 9dpa | 31.33152155 | 24.96273583 | 28.14712869 | -0.31957456 |
| homeostatic | 9dpa | 424.9263182 | 452.2565565 | 438.5914374 | 0.08448346 |
| homeostatic | 9dpa | 91.86171298 | 36.04088043 | 63.95129671 | -1.350290693 |
| homeostatic | 9dpa | 91.86171298 | 36.04088043 | 63.95129671 | -1.350290693 |
| homeostatic | 9dpa | 597.3580104 | 531.586083 | 564.4720467 | -0.170316274 |
| homeostatic | 9dpa | 54.96021147 | 22.30255083 | 38.63138115 | -1.299026256 |
| homeostatic | 9dpa | 52.41403441 | 44.51719958 | 48.46561699 | -0.221952785 |
| homeostatic | 9dpa | 105.9973253 | 136.5117515 | 121.2545384 | 0.362783247 |
| homeostatic | 9dpa | 57.60561702 | 23.14937673 | 40.37749688 | -1.31408014 |
| homeostatic | 9dpa | 299.1559548 | 277.9360017 | 288.5459783 | -0.098938051 |
| homeostatic | 9dpa | 35.00245085 | 56.34609966 | 45.67427525 | 0.683334594 |
| homeostatic | 9dpa | 118.2981912 | 138.5962672 | 128.4472292 | 0.22934418 |
| homeostatic | 9dpa | 47.02912107 | 40.51500988 | 43.77206548 | -0.224046011 |
| homeostatic | 9dpa | 671.8625951 | 691.839471 | 681.8510331 | 0.045678016 |
| homeostatic | 9dpa | 203.3935906 | 233.8955682 | 218.6445794 | 0.199305732 |
| homeostatic | 9dpa | 37.99926861 | 48.51868288 | 43.25897575 | 0.346938093 |
| homeostatic | 9dpa | 1182.58719 | 1110.709068 | 1146.648129 | -0.089874216 |
| homeostatic | 9dpa | 60.30408299 | 73.13758692 | 66.72083496 | 0.278051698 |

| | | | | | |
|---|---|---|---|---|---|
| homeostatic | 9dpa | 138.5826808 | 123.3819483 | 130.9823146 | -0.1696721 |
| homeostatic | 9dpa | 12075.76619 | 12628.81024 | 12352.28821 | 0.064376776 |
| homeostatic | 9dpa | 86.86308731 | 96.86692587 | 91.86500659 | 0.163226282 |
| homeostatic | 9dpa | 49.5651789 | 19.11012673 | 34.33765281 | -1.374471544 |
| homeostatic | 9dpa | 35.07302741 | 60.65426307 | 47.86364524 | 0.78982449 |
| homeostatic | 9dpa | 80.62178431 | 94.34716385 | 87.48447408 | 0.231756651 |
| homeostatic | 9dpa | 21.43415466 | 4.961070427 | 13.19761255 | -2.110839092 |
| homeostatic | 9dpa | 46.54551308 | 22.61450363 | 34.58000836 | -1.040537329 |
| homeostatic | 9dpa | 17.98431146 | 46.24623355 | 32.1152725 | 1.364161543 |
| homeostatic | 9dpa | 228.1326652 | 194.0725597 | 211.1026124 | -0.232112708 |
| homeostatic | 9dpa | 371.9580542 | 359.0134238 | 365.485739 | -0.057080679 |
| homeostatic | 9dpa | 34.60618448 | 29.43226032 | 32.0192224 | -0.222154434 |
| homeostatic | 9dpa | 36.59742213 | 47.39310758 | 41.99526485 | 0.368117007 |
| homeostatic | 9dpa | 107.8857708 | 131.2912862 | 119.5885285 | 0.280430523 |
| homeostatic | 9dpa | 81.53699028 | 74.95339896 | 78.24519462 | -0.119676575 |
| homeostatic | 9dpa | 150.5403406 | 248.2757176 | 199.4080291 | 0.722223254 |
| homeostatic | 9dpa | 1792.923471 | 1725.004455 | 1758.963963 | -0.053740882 |
| homeostatic | 9dpa | 143.9198589 | 110.3067538 | 127.1133063 | -0.388073194 |
| homeostatic | 9dpa | 38.71205702 | 11.91833011 | 25.31519356 | -1.7046153 |
| homeostatic | 9dpa | 38.85618903 | 77.58095625 | 58.21857264 | 0.997668233 |
| homeostatic | 9dpa | 411.8468233 | 458.6721852 | 435.2595043 | 0.157121456 |
| homeostatic | 9dpa | 324.83768 | 134.6166284 | 229.7271542 | -1.270651188 |
| homeostatic | 9dpa | 65.10165568 | 40.32493945 | 52.71329757 | -0.694425265 |
| homeostatic | 9dpa | 61.29045248 | 68.52755102 | 64.90900175 | 0.149726216 |
| homeostatic | 9dpa | 87.8535462 | 103.8536831 | 95.85361466 | 0.24029073 |
| homeostatic | 9dpa | 63.83361733 | 24.00610707 | 43.9198622 | -1.411525662 |
| homeostatic | 9dpa | 63.73755087 | 57.72540996 | 60.73148042 | -0.153442458 |
| homeostatic | 9dpa | 31.62667546 | 105.1104664 | 68.36857095 | 1.732120031 |
| homeostatic | 9dpa | 853.3021876 | 797.717258 | 825.5097228 | -0.097738346 |
| homeostatic | 9dpa | 16.36936851 | 70.13264009 | 43.2510043 | 2.09858194 |
| homeostatic | 9dpa | 147.8279551 | 71.31889925 | 109.5734272 | -1.050736815 |
| homeostatic | 9dpa | 92.81093265 | 126.3366352 | 109.5737839 | 0.442941859 |
| homeostatic | 9dpa | 712.9792922 | 645.2643434 | 679.1218178 | -0.145729595 |
| homeostatic | 9dpa | 70.11669148 | 61.99094332 | 66.0538174 | -0.170956625 |
| homeostatic | 9dpa | 1896.127373 | 1970.441252 | 1933.284312 | 0.055362689 |
| homeostatic | 9dpa | 32.88488371 | 16.40173699 | 24.64331035 | -1.002265809 |
| homeostatic | 9dpa | 257.2999103 | 110.2902876 | 183.7950989 | -1.221805427 |
| homeostatic | 9dpa | 1563.613938 | 1701.376866 | 1632.495402 | 0.121645572 |
| homeostatic | 9dpa | 67.12470849 | 33.71141524 | 50.41806187 | -0.99176373 |
| homeostatic | 9dpa | 291.0949114 | 330.6612944 | 310.8781029 | 0.184502163 |
| homeostatic | 9dpa | 15521.21828 | 14343.95905 | 14932.58866 | -0.113681803 |
| homeostatic | 9dpa | 35.3278555 | 42.98975838 | 39.15880694 | 0.276976886 |
| homeostatic | 9dpa | 40.01975818 | 33.34565354 | 36.68270586 | -0.263331896 |
| homeostatic | 9dpa | 115.8732052 | 192.0053047 | 153.9392549 | 0.728904107 |
| homeostatic | 9dpa | 60.7886463 | 80.80655962 | 70.79760296 | 0.409318507 |

| | | | | | |
|---|---|---|---|---|---|
| homeostatic | 9dpa | 32.38449135 | 64.26738053 | 48.32593594 | 0.987109639 |
| homeostatic | 9dpa | 165.1887509 | 146.4269154 | 155.8078331 | -0.172230165 |
| homeostatic | 9dpa | 239.7627083 | 206.0320106 | 222.8973595 | -0.22330741 |
| homeostatic | 9dpa | 50.22009118 | 43.10972205 | 46.66490661 | -0.215235761 |
| homeostatic | 9dpa | 45.31757176 | 74.09954415 | 59.70855795 | 0.709188025 |
| homeostatic | 9dpa | 32.51900707 | 26.2171996 | 29.36810333 | -0.295265667 |
| homeostatic | 9dpa | 157.3941779 | 168.9336327 | 163.1639053 | 0.098135438 |
| homeostatic | 9dpa | 43.88041709 | 48.5155263 | 46.1979717 | 0.152404098 |
| homeostatic | 9dpa | 113.209677 | 90.91916159 | 102.0644193 | -0.313820079 |
| homeostatic | 9dpa | 82.15271946 | 73.11668314 | 77.6347013 | -0.156707744 |
| homeostatic | 9dpa | 159.2998565 | 180.2231819 | 169.7615192 | 0.173744957 |
| homeostatic | 9dpa | 37.84917207 | 44.85829802 | 41.35373504 | 0.24783201 |
| homeostatic | 9dpa | 22.45642829 | 46.19618174 | 34.32630502 | 1.039205306 |
| homeostatic | 9dpa | 73.60297351 | 88.94448507 | 81.27372929 | 0.267452024 |
| homeostatic | 9dpa | 19.64294048 | 27.59515734 | 23.61904891 | 0.484117162 |
| homeostatic | 9dpa | 7090.981483 | 6094.633736 | 6592.807609 | -0.218448963 |
| homeostatic | 9dpa | 37.81641296 | 50.22216273 | 44.01928785 | 0.409264997 |
| homeostatic | 9dpa | 33.04036485 | 37.5003523 | 35.27035858 | 0.190295792 |
| homeostatic | 9dpa | 22.19273195 | 15.31051828 | 18.75162511 | -0.532495237 |
| homeostatic | 9dpa | 106.6589897 | 130.9623844 | 118.810687 | 0.296637994 |
| homeostatic | 9dpa | 217.146003 | 181.4573168 | 199.3016599 | -0.261640272 |
| homeostatic | 9dpa | 29.83065486 | 73.58138587 | 51.70602037 | 1.30226711 |
| homeostatic | 9dpa | 254.5750072 | 287.4196838 | 270.9973455 | 0.174328761 |
| homeostatic | 9dpa | 554.1227363 | 454.7872124 | 504.4549743 | -0.284863352 |
| homeostatic | 9dpa | 74.3273586 | 67.40247224 | 70.86491542 | -0.147206434 |
| homeostatic | 9dpa | 225.1128787 | 264.538223 | 244.8255508 | 0.232232255 |
| homeostatic | 9dpa | 144972.4022 | 159702.948 | 152337.6751 | 0.139612976 |
| homeostatic | 9dpa | 136.3375158 | 183.2009384 | 159.7692271 | 0.425771611 |
| homeostatic | 9dpa | 86.07916519 | 73.57811062 | 79.82863791 | -0.222064126 |
| homeostatic | 9dpa | 78.27480785 | 51.44035862 | 64.85758323 | -0.612142516 |
| homeostatic | 9dpa | 188.3712814 | 168.7801205 | 178.575701 | -0.158366922 |
| homeostatic | 9dpa | 78.23654327 | 70.84775097 | 74.54214712 | -0.142215508 |
| homeostatic | 9dpa | 48.22930896 | 54.56279577 | 51.39605237 | 0.176765671 |
| homeostatic | 9dpa | 85.76605753 | 50.63082468 | 68.1984411 | -0.758813223 |
| homeostatic | 9dpa | 765.9910117 | 835.9207619 | 800.9558868 | 0.125361783 |
| homeostatic | 9dpa | 88.58525168 | 107.3894168 | 97.98733422 | 0.283881295 |
| homeostatic | 9dpa | 262.5152864 | 228.3824045 | 245.4488455 | -0.200090006 |
| homeostatic | 9dpa | 34.85041128 | 16.70655549 | 25.77848338 | -1.062764044 |
| homeostatic | 9dpa | 11.56781109 | 38.60423547 | 25.08602328 | 1.73607278 |
| homeostatic | 9dpa | 1926.64076 | 1796.750462 | 1861.695611 | -0.10134155 |
| homeostatic | 9dpa | 1502.205887 | 1590.822849 | 1546.514368 | 0.083771393 |
| homeostatic | 9dpa | 56.96625955 | 47.60409338 | 52.28517646 | -0.249002175 |
| homeostatic | 9dpa | 51.19435884 | 41.84733639 | 46.52084761 | -0.293866754 |
| homeostatic | 9dpa | 135.9295547 | 125.0175062 | 130.4735305 | -0.110928616 |
| homeostatic | 9dpa | 31.75601775 | 26.63042533 | 29.19322154 | -0.242169022 |

| | | | | | |
|---|---|---|---|---|---|
| homeostatic | 9dpa | 146.9827344 | 126.0028188 | 136.4927766 | -0.228262398 |
| homeostatic | 9dpa | 25.58546462 | 51.01552227 | 38.30049345 | 0.994492618 |
| homeostatic | 9dpa | 36.85499715 | 31.8921562 | 34.37357667 | -0.209211559 |
| homeostatic | 9dpa | 44.52380798 | 30.13538985 | 37.32959892 | -0.561775277 |
| homeostatic | 9dpa | 169.4749988 | 126.4463726 | 147.9606857 | -0.426070852 |
| homeostatic | 9dpa | 15.57996749 | 66.20583273 | 40.89290011 | 2.087863896 |
| homeostatic | 9dpa | 22.39489502 | 31.27896541 | 26.83693022 | 0.489484132 |
| homeostatic | 9dpa | 42.09266188 | 106.6346879 | 74.3636749 | 1.341082948 |
| homeostatic | 9dpa | 142.4096856 | 171.6819605 | 157.0458231 | 0.272637325 |
| homeostatic | 9dpa | 27.29120581 | 38.01013939 | 32.6506726 | 0.473241457 |
| homeostatic | 9dpa | 46.82018013 | 33.80651253 | 40.31334633 | -0.465312932 |
| homeostatic | 9dpa | 11.96318932 | 50.81880311 | 31.39099622 | 2.088193803 |
| homeostatic | 9dpa | 39.866498 | 49.10385017 | 44.48517408 | 0.296836578 |
| homeostatic | 9dpa | 718.6650285 | 595.8549848 | 657.2600067 | -0.270143278 |
| homeostatic | 9dpa | 76.37206936 | 64.45415376 | 70.41311156 | -0.237854818 |
| homeostatic | 9dpa | 340.2212722 | 319.4961758 | 329.858724 | -0.089214838 |
| homeostatic | 9dpa | 169.5047624 | 131.8576911 | 150.6812268 | -0.364707431 |
| homeostatic | 9dpa | 201.3773297 | 189.9796254 | 195.6784776 | -0.091597276 |
| homeostatic | 9dpa | 53.35520832 | 43.89513433 | 48.62517133 | -0.283303495 |
| homeostatic | 9dpa | 349.4339794 | 312.5599552 | 330.9969673 | -0.161017486 |
| homeostatic | 9dpa | 208.4940275 | 190.3033073 | 199.3986674 | -0.133146103 |
| homeostatic | 9dpa | 84.26397554 | 121.0153272 | 102.6396514 | 0.52414875 |
| homeostatic | 9dpa | 43.02715632 | 88.41673384 | 65.72194508 | 1.038189961 |
| homeostatic | 9dpa | 993.113913 | 1029.572171 | 1011.343042 | 0.052848715 |
| homeostatic | 9dpa | 170.3220996 | 284.8245117 | 227.5733056 | 0.741491659 |
| homeostatic | 9dpa | 60.08379903 | 45.48918639 | 52.78649271 | -0.391974006 |
| homeostatic | 9dpa | 20.31960125 | 29.6588175 | 24.98920938 | 0.536646051 |
| homeostatic | 9dpa | 75.53671218 | 46.73237039 | 61.13454128 | -0.689933857 |
| homeostatic | 9dpa | 96.73549069 | 88.40413718 | 92.56981393 | -0.130997339 |
| homeostatic | 9dpa | 30.5009865 | 101.8811726 | 66.19107958 | 1.739329124 |
| homeostatic | 9dpa | 113.7269277 | 100.2832898 | 107.0051087 | -0.173325985 |
| homeostatic | 9dpa | 33.56730728 | 29.9091784 | 31.73824284 | -0.179951397 |
| homeostatic | 9dpa | 110.4904354 | 366.4197286 | 238.455082 | 1.729500519 |
| homeostatic | 9dpa | 220.7704425 | 254.9472268 | 237.8588346 | 0.205295684 |
| homeostatic | 9dpa | 55.02156548 | 48.34659377 | 51.68407962 | -0.189131527 |
| homeostatic | 9dpa | 60.21679059 | 69.03421153 | 64.62550106 | 0.202241286 |
| homeostatic | 9dpa | 872.9324715 | 905.1180353 | 889.0252534 | 0.050551639 |
| homeostatic | 9dpa | 83.87633227 | 78.64182215 | 81.25907721 | -0.104696261 |
| homeostatic | 9dpa | 37.21652234 | 157.4480843 | 97.33230331 | 2.080830848 |
| homeostatic | 9dpa | 21.30351535 | 28.90715591 | 25.10533563 | 0.428912891 |
| homeostatic | 9dpa | 70.79644782 | 87.83415495 | 79.31530139 | 0.30424737 |
| homeostatic | 9dpa | 18.16190704 | 29.63977611 | 23.90084157 | 0.70318672 |
| homeostatic | 9dpa | 18.40824253 | 9.034582124 | 13.72141233 | -1.027350314 |
| homeostatic | 9dpa | 26.09470262 | 7.840807456 | 16.96775504 | -1.735960052 |
| homeostatic | 9dpa | 391.224623 | 414.4216923 | 402.8231577 | 0.081705919 |

| | | | | | |
|---|---|---|---|---|---|
| homeostatic | 9dpa | 247.6551177 | 261.4158914 | 254.5355045 | 0.072903094 |
| homeostatic | 9dpa | 92.13665933 | 36.28026303 | 64.20846118 | -1.343743934 |
| homeostatic | 9dpa | 217.4014056 | 193.2771927 | 205.3392992 | -0.176104507 |
| homeostatic | 9dpa | 58.44140369 | 73.10559207 | 65.77349788 | 0.329061944 |
| homeostatic | 9dpa | 43.78788877 | 111.3241086 | 77.55599867 | 1.345887089 |
| homeostatic | 9dpa | 39.97115407 | 55.55985559 | 47.76550483 | 0.476656571 |
| homeostatic | 9dpa | 59.8055789 | 95.54848216 | 77.67703053 | 0.676565416 |
| homeostatic | 9dpa | 216.7162184 | 157.6873031 | 187.2017608 | -0.456259902 |
| homeostatic | 9dpa | 37.21895131 | 43.68573497 | 40.45234314 | 0.222845278 |
| homeostatic | 9dpa | 76.13734112 | 153.8129594 | 114.9751503 | 1.014881898 |
| homeostatic | 9dpa | 139.9078272 | 111.6463972 | 125.7771122 | -0.328696549 |
| homeostatic | 9dpa | 20.7659392 | 32.23305405 | 26.49949662 | 0.639883197 |
| homeostatic | 9dpa | 79.10796162 | 23.57257734 | 51.34026948 | -1.748715184 |
| homeostatic | 9dpa | 140.627197 | 153.6866819 | 147.1569394 | 0.129248956 |
| homeostatic | 9dpa | 40.92953287 | 12.52079679 | 26.72516483 | -1.708403429 |
| homeostatic | 9dpa | 99.00555608 | 80.8706128 | 89.93808444 | -0.286459374 |
| homeostatic | 9dpa | 56.62313317 | 22.7785684 | 39.70085079 | -1.310825297 |
| homeostatic | 9dpa | 1587.525944 | 1659.34316 | 1623.434552 | 0.06485318 |
| homeostatic | 9dpa | 108.2989099 | 126.6197509 | 117.4593304 | 0.228681124 |
| homeostatic | 9dpa | 173.5209508 | 144.3817613 | 158.9513561 | -0.263315711 |
| homeostatic | 9dpa | 52.64689035 | 57.83692284 | 55.24190659 | 0.132099979 |
| homeostatic | 9dpa | 23.7336215 | 14.20634793 | 18.96998471 | -0.736496428 |
| homeostatic | 9dpa | 79.70469636 | 70.87483435 | 75.28976535 | -0.161697229 |
| homeostatic | 9dpa | 599.0127217 | 549.0878511 | 574.0502864 | -0.124501049 |
| homeostatic | 9dpa | 88.00527323 | 34.04596838 | 61.0256208 | -1.368520563 |
| homeostatic | 9dpa | 73.68473247 | 56.34062252 | 65.0126775 | -0.392301259 |
| homeostatic | 9dpa | 11.50045792 | 48.70555259 | 30.10300525 | 2.080503276 |
| homeostatic | 9dpa | 38.01856525 | 33.33593856 | 35.6772519 | -0.181172827 |
| homeostatic | 9dpa | 26.29674353 | 10.7020238 | 18.49938366 | -1.299926452 |
| homeostatic | 9dpa | 35.94007418 | 25.45923538 | 30.69965478 | -0.498631525 |
| homeostatic | 9dpa | 344.6929757 | 307.8986722 | 326.2958239 | -0.164101493 |
| homeostatic | 9dpa | 344.6929757 | 307.8986722 | 326.2958239 | -0.164101493 |
| homeostatic | 9dpa | 344.6929757 | 307.8986722 | 326.2958239 | -0.164101493 |
| homeostatic | 9dpa | 112.1467055 | 180.1139479 | 146.1303267 | 0.68381074 |
| homeostatic | 9dpa | 750.2604282 | 811.4196433 | 780.8400357 | 0.114441349 |
| homeostatic | 9dpa | 32.00213637 | 52.0559721 | 42.02905423 | 0.70145494 |
| homeostatic | 9dpa | 320.230398 | 250.2766094 | 285.2535037 | -0.356434931 |
| homeostatic | 9dpa | 73.34973998 | 84.86421392 | 79.10697695 | 0.217053175 |
| homeostatic | 9dpa | 569.8792803 | 503.2732874 | 536.5762839 | -0.181432956 |
| homeostatic | 9dpa | 73.18100689 | 106.9326378 | 90.05682233 | 0.547847144 |
| homeostatic | 9dpa | 18880.87505 | 17961.82482 | 18421.34994 | -0.071936074 |
| homeostatic | 9dpa | 70.72206639 | 54.43300862 | 62.57753751 | -0.376336817 |
| homeostatic | 9dpa | 2413.793862 | 2312.092077 | 2362.94297 | -0.063179934 |
| homeostatic | 9dpa | 66.55285903 | 94.85927327 | 80.70606615 | 0.508159307 |
| homeostatic | 9dpa | 24.5114528 | 32.9724737 | 28.74196325 | 0.433901367 |

| | | | | | |
|---|---|---|---|---|---|
| homeostatic | 9dpa | 104.4783682 | 60.80833798 | 82.6433531 | -0.780137089 |
| homeostatic | 9dpa | 123.6981713 | 57.84065951 | 90.76941542 | -1.097715011 |
| homeostatic | 9dpa | 333.7511309 | 357.7471306 | 345.7491307 | 0.099245872 |
| homeostatic | 9dpa | 72.29992462 | 34.88823355 | 53.59407909 | -1.054371329 |
| homeostatic | 9dpa | 428.1782276 | 491.6177357 | 459.8979817 | 0.197917488 |
| homeostatic | 9dpa | 110.5335177 | 97.87229504 | 104.2029064 | -0.180052945 |
| homeostatic | 9dpa | 16.92795613 | 42.45982016 | 29.69388815 | 1.324330343 |
| homeostatic | 9dpa | 27.16738511 | 10.84980756 | 19.00859633 | -1.330263972 |
| homeostatic | 9dpa | 25.77078204 | 52.90473682 | 39.33775943 | 1.037291594 |
| homeostatic | 9dpa | 41.33232809 | 34.23577429 | 37.78405119 | -0.281900634 |
| homeostatic | 9dpa | 10.28216921 | 25.49302655 | 17.88759788 | 1.309311578 |
| homeostatic | 9dpa | 519.6440321 | 538.2399762 | 528.9420041 | 0.050704061 |
| homeostatic | 9dpa | 63.72584956 | 77.82442619 | 70.77513787 | 0.298327136 |
| homeostatic | 9dpa | 139.4406801 | 118.1549305 | 128.7978053 | -0.24024104 |
| homeostatic | 9dpa | 40.65928638 | 16.18583295 | 28.42255967 | -1.331560078 |
| homeostatic | 9dpa | 489.5111642 | 414.8211213 | 452.1661427 | -0.237802608 |
| homeostatic | 9dpa | 137.1423734 | 94.7457614 | 115.9440674 | -0.534623008 |
| homeostatic | 9dpa | 133.7202659 | 122.7825901 | 128.251428 | -0.126449764 |
| homeostatic | 9dpa | 225.8796784 | 281.3625419 | 253.6211102 | 0.316476914 |
| homeostatic | 9dpa | 127.2712347 | 143.9303946 | 135.6008147 | 0.179180512 |
| homeostatic | 9dpa | 4277.573802 | 4591.86733 | 4434.720566 | 0.102179334 |
| homeostatic | 9dpa | 745.6362526 | 605.997899 | 675.8170758 | -0.298820064 |
| homeostatic | 9dpa | 82.17411254 | 73.15216201 | 77.66313728 | -0.169265007 |
| homeostatic | 9dpa | 63.69646495 | 19.57925288 | 41.63785891 | -1.703587953 |
| homeostatic | 9dpa | 12.99156231 | 41.04814738 | 27.01985485 | 1.659728799 |
| homeostatic | 9dpa | 91.36592457 | 102.1062694 | 96.73609697 | 0.163330985 |
| homeostatic | 9dpa | 32.64889216 | 29.12842818 | 30.88866017 | -0.161301644 |
| homeostatic | 9dpa | 40.15829482 | 27.73855246 | 33.94842364 | -0.531256683 |
| homeostatic | 9dpa | 134.7436918 | 82.36816441 | 108.5559281 | -0.707162814 |
| homeostatic | 9dpa | 422.5692173 | 379.5482032 | 401.0587102 | -0.151914062 |
| homeostatic | 9dpa | 41.02820514 | 45.11004478 | 43.06912496 | 0.142098002 |
| homeostatic | 9dpa | 12.63341627 | 31.56358942 | 22.09850284 | 1.319943022 |
| homeostatic | 9dpa | 169.4644022 | 129.1200728 | 149.2922375 | -0.390749009 |
| homeostatic | 9dpa | 102.6950854 | 91.47370769 | 97.08439656 | -0.159160768 |
| homeostatic | 9dpa | 31.74339656 | 27.28415343 | 29.51377499 | -0.205778859 |
| homeostatic | 9dpa | 44.49290428 | 69.36322395 | 56.92806411 | 0.639380595 |
| homeostatic | 9dpa | 24.08031596 | 38.58819591 | 31.33425594 | 0.67721274 |
| homeostatic | 9dpa | 51.5495612 | 42.275979 | 46.9127701 | -0.283169488 |
| homeostatic | 9dpa | 86.27869118 | 78.77709408 | 82.52789263 | -0.126370177 |
| homeostatic | 9dpa | 22.81352382 | 73.65442617 | 48.23397499 | 1.691129321 |
| homeostatic | 9dpa | 43.82979265 | 57.51503978 | 50.67241621 | 0.387047976 |
| homeostatic | 9dpa | 238.3305225 | 289.1224738 | 263.7264982 | 0.279240229 |
| homeostatic | 9dpa | 27.01615244 | 16.77080531 | 21.89347888 | -0.683456695 |
| homeostatic | 9dpa | 57.54276407 | 39.36345158 | 48.45310783 | -0.551019275 |
| homeostatic | 9dpa | 5608.602691 | 5811.050671 | 5709.826681 | 0.050852003 |

| | | | | | |
|---|---|---|---|---|---|
| homeostatic | 9dpa | 33.43538283 | 20.03078757 | 26.7330852 | -0.738386985 |
| homeostatic | 9dpa | 129.0318159 | 107.8351376 | 118.4334767 | -0.262356587 |
| homeostatic | 9dpa | 44.39957405 | 35.08344557 | 39.74150981 | -0.346147941 |
| homeostatic | 9dpa | 433.8458989 | 557.5337376 | 495.6898182 | 0.362492578 |
| homeostatic | 9dpa | 29.84084063 | 7.087243467 | 18.46404205 | -2.073772098 |
| homeostatic | 9dpa | 141.6685887 | 170.5603619 | 156.1144753 | 0.268411091 |
| homeostatic | 9dpa | 41.48248533 | 12.57673539 | 27.02961036 | -1.722213733 |
| homeostatic | 9dpa | 30.44715115 | 50.27992582 | 40.36353849 | 0.725673236 |
| homeostatic | 9dpa | 356.19966 | 338.8079115 | 347.5037858 | -0.065265431 |
| homeostatic | 9dpa | 73.72898126 | 93.64220223 | 83.68559175 | 0.341586026 |
| homeostatic | 9dpa | 64.29580292 | 76.36439518 | 70.33009905 | 0.244430696 |
| homeostatic | 9dpa | 12.21206857 | 51.27071032 | 31.74138945 | 2.069277345 |
| homeostatic | 9dpa | 24.75439925 | 35.4974752 | 30.12593722 | 0.51099275 |
| homeostatic | 9dpa | 29.43774557 | 12.04294213 | 20.74034385 | -1.284152699 |
| homeostatic | 9dpa | 42.88530698 | 21.89327322 | 32.3892901 | -0.964855815 |
| homeostatic | 9dpa | 43.48659039 | 76.25346734 | 59.87002886 | 0.808678141 |
| homeostatic | 9dpa | 95.08138306 | 133.0163638 | 114.0488734 | 0.482919207 |
| homeostatic | 9dpa | 672.2891022 | 517.4260921 | 594.8575972 | -0.378015053 |
| homeostatic | 9dpa | 78.80736247 | 87.68876812 | 83.2480653 | 0.163222694 |
| homeostatic | 9dpa | 169.8193909 | 82.54000524 | 126.1796981 | -1.040336493 |
| homeostatic | 9dpa | 67.98004658 | 21.31995744 | 44.65000201 | -1.673653425 |
| homeostatic | 9dpa | 66.81030764 | 40.13258583 | 53.47144673 | -0.732748396 |
| homeostatic | 9dpa | 209.3577769 | 193.4430208 | 201.4003989 | -0.112183294 |
| homeostatic | 9dpa | 71.31931252 | 22.30782552 | 46.81356902 | -1.675994438 |
| homeostatic | 9dpa | 71.70873761 | 299.5773544 | 185.643046 | 2.062333943 |
| homeostatic | 9dpa | 34.33466457 | 55.79213249 | 45.06339853 | 0.699037649 |
| homeostatic | 9dpa | 29.20177793 | 11.69656784 | 20.44917288 | -1.314832562 |
| homeostatic | 9dpa | 100.8014216 | 93.33200234 | 97.06671195 | -0.114527716 |
| homeostatic | 9dpa | 218.3284532 | 233.5960977 | 225.9622754 | 0.094634954 |
| homeostatic | 9dpa | 513.2364104 | 484.6183785 | 498.9273944 | -0.086285037 |
| homeostatic | 9dpa | 49.65966215 | 60.663556 | 55.16160908 | 0.283766386 |
| homeostatic | 9dpa | 41.79884493 | 31.18188619 | 36.49036556 | -0.425254551 |
| homeostatic | 9dpa | 33.26243535 | 26.88917142 | 30.07580338 | -0.317866762 |
| homeostatic | 9dpa | 31.68984227 | 41.73693124 | 36.71338675 | 0.403761144 |
| homeostatic | 9dpa | 62.60099165 | 14.97473201 | 38.78786183 | -2.064096272 |
| homeostatic | 9dpa | 31.47660099 | 81.97610353 | 56.72635226 | 1.379666212 |
| homeostatic | 9dpa | 51.33288431 | 29.64554068 | 40.48921249 | -0.791529499 |
| homeostatic | 9dpa | 37.59623314 | 24.15866308 | 30.87744811 | -0.639176099 |
| homeostatic | 9dpa | 9.152032789 | 28.91542083 | 19.03372681 | 1.662071217 |
| homeostatic | 9dpa | 89.38058 | 72.69788324 | 81.03923162 | -0.302070826 |
| homeostatic | 9dpa | 269.0702394 | 305.1311786 | 287.100709 | 0.181674145 |
| homeostatic | 9dpa | 82.41237107 | 19.7020578 | 51.05721443 | -2.062332163 |
| homeostatic | 9dpa | 180.7303153 | 166.9021789 | 173.8162471 | -0.109027352 |
| homeostatic | 9dpa | 82.24402943 | 64.13097451 | 73.18750197 | -0.357063374 |
| homeostatic | 9dpa | 314.2463052 | 239.925127 | 277.0857161 | -0.38767294 |

| | | | | | |
|---|---|---|---|---|---|
| homeostatic | 9dpa | 6269.040734 | 6400.992308 | 6335.016521 | 0.030824828 |
| homeostatic | 9dpa | 56.43125613 | 68.45236944 | 62.44181279 | 0.279335834 |
| homeostatic | 9dpa | 79.03435318 | 46.45893255 | 62.74664287 | -0.766821142 |
| homeostatic | 9dpa | 32.83331643 | 19.17816087 | 26.00573865 | -0.77003537 |
| homeostatic | 9dpa | 42.54775477 | 33.95956561 | 38.25366019 | -0.326361314 |
| homeostatic | 9dpa | 32.3394137 | 26.72786924 | 29.53364147 | -0.267639324 |
| homeostatic | 9dpa | 181.2583918 | 148.756297 | 165.0073444 | -0.286570468 |
| homeostatic | 9dpa | 15.58987477 | 38.07738947 | 26.83363212 | 1.287860904 |
| homeostatic | 9dpa | 243.1912571 | 141.4690791 | 192.3301681 | -0.78119802 |
| homeostatic | 9dpa | 47.73889048 | 76.91082815 | 62.32485932 | 0.689295788 |
| homeostatic | 9dpa | 57.74725101 | 39.32453576 | 48.53589338 | -0.549790653 |
| homeostatic | 9dpa | 18.65201955 | 29.33119078 | 23.99160517 | 0.651262409 |
| homeostatic | 9dpa | 13.93727253 | 28.09748087 | 21.0173767 | 1.00696046 |
| homeostatic | 9dpa | 314.5967404 | 243.9521545 | 279.2744475 | -0.367288237 |
| homeostatic | 9dpa | 38.12796202 | 34.35547995 | 36.24172099 | -0.150323541 |
| homeostatic | 9dpa | 341.8578078 | 367.6231766 | 354.7404922 | 0.100963397 |
| homeostatic | 9dpa | 322.199663 | 364.5712406 | 343.3854518 | 0.180063364 |
| homeostatic | 9dpa | 37.51192729 | 49.13427047 | 43.32309888 | 0.391422835 |
| homeostatic | 9dpa | 721.319569 | 832.7665099 | 777.0430395 | 0.206305341 |
| homeostatic | 9dpa | 59212.6706 | 65983.52935 | 62598.09998 | 0.156197935 |
| homeostatic | 9dpa | 120.2622619 | 148.655909 | 134.4590855 | 0.301949379 |
| homeostatic | 9dpa | 14.70610912 | 24.62724763 | 19.66667838 | 0.738851311 |
| homeostatic | 9dpa | 17.23605905 | 34.03975726 | 25.63790815 | 0.985055007 |
| homeostatic | 9dpa | 167.10429 | 343.8222858 | 255.4632879 | 1.040466682 |
| homeostatic | 9dpa | 74.9341885 | 60.35490689 | 67.6445477 | -0.308337857 |
| homeostatic | 9dpa | 19.69224058 | 33.89154164 | 26.79189111 | 0.778623535 |
| homeostatic | 9dpa | 13.90292185 | 44.93579062 | 29.41935624 | 1.690947909 |
| homeostatic | 9dpa | 59.94598681 | 69.17228936 | 64.55913809 | 0.209892383 |
| homeostatic | 9dpa | 100.1216721 | 31.2185091 | 65.67009058 | -1.681568342 |
| homeostatic | 9dpa | 81.27751139 | 71.92731183 | 76.60241161 | -0.175607996 |
| homeostatic | 9dpa | 37.18304081 | 75.90661096 | 56.54482589 | 1.031186777 |
| homeostatic | 9dpa | 10.57212079 | 44.05877078 | 27.31544579 | 2.059695373 |
| homeostatic | 9dpa | 119.2100484 | 99.39193256 | 109.3009905 | -0.265582705 |
| homeostatic | 9dpa | 54.7040146 | 90.35709426 | 72.53055443 | 0.724144145 |
| homeostatic | 9dpa | 50.76131571 | 44.01046947 | 47.38589259 | -0.215436296 |
| homeostatic | 9dpa | 118.4845596 | 72.30131085 | 95.39293521 | -0.713940502 |
| homeostatic | 9dpa | 652.5762199 | 624.0436438 | 638.3099319 | -0.066130114 |
| homeostatic | 9dpa | 53.15665579 | 32.98158948 | 43.06912263 | -0.693835324 |
| homeostatic | 9dpa | 183.4573126 | 170.7467482 | 177.1020304 | -0.109464544 |
| homeostatic | 9dpa | 454.8706674 | 476.5655033 | 465.7180853 | 0.071515643 |
| homeostatic | 9dpa | 425.5490596 | 387.2328535 | 406.3909565 | -0.136522235 |
| homeostatic | 9dpa | 28.85999402 | 119.8820127 | 74.37100337 | 2.054448984 |
| homeostatic | 9dpa | 898.1962203 | 922.7480022 | 910.4721113 | 0.042092962 |
| homeostatic | 9dpa | 64.49232071 | 58.197259 | 61.34478985 | -0.142261293 |
| homeostatic | 9dpa | 1743.421117 | 1595.966126 | 1669.693622 | -0.127590472 |

| | | | | | |
|---|---|---|---|---|---|
| homeostatic | 9dpa | 83.80647902 | 109.2662282 | 96.53635358 | 0.38368667 |
| homeostatic | 9dpa | 170.3607408 | 152.3975409 | 161.3791408 | -0.158567644 |
| homeostatic | 9dpa | 90.96317846 | 84.17853387 | 87.57085617 | -0.120005658 |
| homeostatic | 9dpa | 6.933358174 | 28.89292849 | 17.91314333 | 2.061126338 |
| homeostatic | 9dpa | 53.0873298 | 30.11300982 | 41.60016981 | -0.811810709 |
| homeostatic | 9dpa | 21.27091425 | 34.31578119 | 27.79334772 | 0.694021946 |
| homeostatic | 9dpa | 12875.47826 | 12436.69085 | 12656.08456 | -0.050044431 |
| homeostatic | 9dpa | 31.49638938 | 26.51078928 | 29.00358933 | -0.233008023 |
| homeostatic | 9dpa | 482.8855122 | 502.3463241 | 492.6159182 | 0.054981751 |
| homeostatic | 9dpa | 15.82506136 | 25.97784204 | 20.9014517 | 0.720657043 |
| homeostatic | 9dpa | 84.28369011 | 33.81348215 | 59.04858613 | -1.318040553 |
| homeostatic | 9dpa | 69.540236 | 110.0662088 | 89.80322238 | 0.66246465 |
| homeostatic | 9dpa | 191.9056629 | 232.4729796 | 212.1893213 | 0.275262975 |
| homeostatic | 9dpa | 318.9458495 | 301.2181142 | 310.0819818 | -0.080344291 |
| homeostatic | 9dpa | 430.2298799 | 404.8784193 | 417.5541496 | -0.084262431 |
| homeostatic | 9dpa | 58.34701851 | 52.80101851 | 55.57401851 | -0.145833484 |
| homeostatic | 9dpa | 80.19893507 | 39.68631339 | 59.94262423 | -1.016997001 |
| homeostatic | 9dpa | 988.6099229 | 1026.274488 | 1007.442205 | 0.057257528 |
| homeostatic | 9dpa | 47.96783364 | 36.21657257 | 42.0922031 | -0.408591617 |
| homeostatic | 9dpa | 28.74231278 | 46.1547455 | 37.44852914 | 0.679383758 |
| homeostatic | 9dpa | 34.85016831 | 25.46538215 | 30.15777523 | -0.461969411 |
| homeostatic | 9dpa | 41.28092453 | 34.71319708 | 37.99706081 | -0.24517353 |
| homeostatic | 9dpa | 668.0585291 | 719.1890718 | 693.6238005 | 0.105925664 |
| homeostatic | 9dpa | 462.2582021 | 433.974841 | 448.1165216 | -0.088342667 |
| homeostatic | 9dpa | 93.09801262 | 28.93422795 | 61.01612028 | -1.686399836 |
| homeostatic | 9dpa | 4514.737185 | 4637.084248 | 4575.910717 | 0.038785764 |
| homeostatic | 9dpa | 59.33586182 | 80.70055319 | 70.0182075 | 0.438262455 |
| homeostatic | 9dpa | 40.71028178 | 61.67934784 | 51.19481481 | 0.601042384 |
| homeostatic | 9dpa | 236.9108509 | 262.1872241 | 249.5490375 | 0.142554489 |
| homeostatic | 9dpa | 461.2272687 | 343.0680495 | 402.1476591 | -0.426875314 |
| homeostatic | 9dpa | 113.9485925 | 97.50308821 | 105.7258403 | -0.228180275 |
| homeostatic | 9dpa | 72.61809289 | 89.83927465 | 81.22868377 | 0.303271686 |
| homeostatic | 9dpa | 93.33305289 | 83.43701378 | 88.38503333 | -0.170815252 |
| homeostatic | 9dpa | 301.2621507 | 284.9216498 | 293.0919002 | -0.085314259 |
| homeostatic | 9dpa | 56.9358989 | 17.92638458 | 37.43114174 | -1.666076949 |
| homeostatic | 9dpa | 78.76843563 | 24.87328367 | 51.82085965 | -1.663594359 |
| homeostatic | 9dpa | 44.07931433 | 39.6300975 | 41.85470591 | -0.152154927 |
| homeostatic | 9dpa | 41.57093681 | 105.8602721 | 73.71560446 | 1.347389308 |
| homeostatic | 9dpa | 8.624624859 | 35.80095609 | 22.21279047 | 2.054501833 |
| homeostatic | 9dpa | 15.33004353 | 47.43541984 | 31.38273169 | 1.63003504 |
| homeostatic | 9dpa | 61.94901491 | 48.46000328 | 55.20450909 | -0.353762036 |
| homeostatic | 9dpa | 297.4407383 | 315.3941217 | 306.41743 | 0.089948603 |
| homeostatic | 9dpa | 314.2192953 | 260.9126578 | 287.5659766 | -0.268384101 |
| homeostatic | 9dpa | 29.51503694 | 46.36910965 | 37.94207329 | 0.650193342 |
| homeostatic | 9dpa | 168.8402591 | 138.3802316 | 153.6102453 | -0.283776695 |

| | | | | | |
|---|---|---|---|---|---|
| homeostatic | 9dpa | 41.04247041 | 32.5508553 | 36.79666286 | -0.343318068 |
| homeostatic | 9dpa | 188.9751629 | 170.7298187 | 179.8524908 | -0.153207462 |
| homeostatic | 9dpa | 395.478137 | 359.8327481 | 377.6554425 | -0.136348171 |
| homeostatic | 9dpa | 29.45931374 | 16.65248803 | 23.05590089 | -0.827672235 |
| homeostatic | 9dpa | 110.2097795 | 251.5318652 | 180.8708224 | 1.190592199 |
| homeostatic | 9dpa | 142.7479354 | 163.7474583 | 153.2476969 | 0.19808949 |
| homeostatic | 9dpa | 523.7285314 | 501.5731704 | 512.6508509 | -0.060207474 |
| homeostatic | 9dpa | 299.2646922 | 265.8587005 | 282.5616963 | -0.169398584 |
| homeostatic | 9dpa | 14.94725283 | 29.36591728 | 22.15658505 | 0.972878035 |
| homeostatic | 9dpa | 99.44222688 | 110.516773 | 104.9795 | 0.159458805 |
| homeostatic | 9dpa | 508.6757406 | 420.1945411 | 464.4351409 | -0.276257781 |
| homeostatic | 9dpa | 66.79091953 | 21.06614842 | 43.92853397 | -1.66512205 |
| homeostatic | 9dpa | 79.5700062 | 72.68571697 | 76.12786159 | -0.127361102 |
| homeostatic | 9dpa | 152.9265469 | 111.3664276 | 132.1464872 | -0.456217335 |
| homeostatic | 9dpa | 36.52606115 | 53.79112667 | 45.15859391 | 0.560059196 |
| homeostatic | 9dpa | 91.49238565 | 83.00244956 | 87.2474176 | -0.133532801 |
| homeostatic | 9dpa | 55.8157957 | 50.22997091 | 53.0228833 | -0.151473287 |
| homeostatic | 9dpa | 1031.724981 | 1075.37728 | 1053.551131 | 0.062069736 |
| homeostatic | 9dpa | 29.35302438 | 25.72800169 | 27.54051303 | -0.200692939 |
| homeostatic | 9dpa | 40.22265945 | 53.16607911 | 46.69436928 | 0.399998127 |
| homeostatic | 9dpa | 98.43959434 | 104.8080497 | 101.623822 | 0.089725386 |
| homeostatic | 9dpa | 35.72856734 | 31.37027003 | 33.54941868 | -0.182828675 |
| homeostatic | 9dpa | 354.3377962 | 294.596181 | 324.4669886 | -0.268034613 |
| homeostatic | 9dpa | 28.6549276 | 35.36564839 | 32.010288 | 0.305260858 |
| homeostatic | 9dpa | 62.37644944 | 191.3310554 | 126.8537524 | 1.616957243 |
| homeostatic | 9dpa | 154.1024153 | 168.8873791 | 161.4948972 | 0.12546615 |
| homeostatic | 9dpa | 60.08474099 | 68.37550566 | 64.23012332 | 0.17496059 |
| homeostatic | 9dpa | 31.48977452 | 7.614270513 | 19.55202252 | -2.049009093 |
| homeostatic | 9dpa | 222.2865709 | 400.1669236 | 311.2267473 | 0.848222493 |
| homeostatic | 9dpa | 20.28657533 | 39.81418025 | 30.05037779 | 0.975761627 |
| homeostatic | 9dpa | 558.7060938 | 535.0587748 | 546.8824343 | -0.064716543 |
| homeostatic | 9dpa | 114.7064865 | 81.8842555 | 98.29537099 | -0.486750105 |
| homeostatic | 9dpa | 342.6218413 | 182.6482004 | 262.6350209 | -0.908228796 |
| homeostatic | 9dpa | 90.69885666 | 73.32955551 | 82.01420609 | -0.307771342 |
| homeostatic | 9dpa | 511.2577405 | 531.3688187 | 521.3132796 | 0.050967724 |
| homeostatic | 9dpa | 170.6296333 | 201.9400935 | 186.2848634 | 0.242008896 |
| homeostatic | 9dpa | 340.8031782 | 323.4128418 | 332.10801 | -0.074441495 |
| homeostatic | 9dpa | 181.0223379 | 193.5735809 | 187.2979594 | 0.093558628 |
| homeostatic | 9dpa | 39.09867867 | 62.4278165 | 50.76324759 | 0.676756696 |
| homeostatic | 9dpa | 840.919751 | 999.5830145 | 920.2513828 | 0.248477281 |
| homeostatic | 9dpa | 38.94097779 | 19.13407024 | 29.03752402 | -1.027690817 |
| homeostatic | 9dpa | 23.70724104 | 28.76069548 | 26.23396826 | 0.279994718 |
| homeostatic | 9dpa | 228.4166594 | 131.2587587 | 179.837709 | -0.800450073 |
| homeostatic | 9dpa | 3571.593951 | 3723.891209 | 3647.74258 | 0.06111502 |
| homeostatic | 9dpa | 30.67986721 | 50.2377593 | 40.45881326 | 0.713092222 |

| | | | | | |
|---|---|---|---|---|---|
| homeostatic | 9dpa | 143.2217387 | 166.7403357 | 154.9810372 | 0.221137002 |
| homeostatic | 9dpa | 56046.27264 | 61010.55681 | 58528.41473 | 0.122442 |
| homeostatic | 9dpa | 906.6817041 | 1011.756328 | 959.2190163 | 0.159098116 |
| homeostatic | 9dpa | 149.8660778 | 92.01549842 | 120.9407881 | -0.704597498 |
| homeostatic | 9dpa | 36.6406038 | 26.74814994 | 31.69437687 | -0.45963568 |
| homeostatic | 9dpa | 61.27444222 | 66.89835493 | 64.08639858 | 0.122379536 |
| homeostatic | 9dpa | 32.6383869 | 24.44848144 | 28.54343417 | -0.410609693 |
| homeostatic | 9dpa | 12.75528235 | 32.15969809 | 22.45749022 | 1.332805951 |
| homeostatic | 9dpa | 36.99715392 | 33.14685125 | 35.07200258 | -0.159493767 |
| homeostatic | 9dpa | 37.40046716 | 28.55415856 | 32.97731286 | -0.381175267 |
| homeostatic | 9dpa | 213.7537251 | 232.9338052 | 223.3437652 | 0.120477595 |
| homeostatic | 9dpa | 140.8059131 | 175.2863462 | 158.0461296 | 0.316773385 |
| homeostatic | 9dpa | 89.09308181 | 70.6158761 | 79.85447895 | -0.334176644 |
| homeostatic | 9dpa | 155.3791259 | 208.0094314 | 181.6942787 | 0.421103234 |
| homeostatic | 9dpa | 60.53339009 | 69.69471702 | 65.11405355 | 0.205391935 |
| homeostatic | 9dpa | 47.57445691 | 19.77316975 | 33.67381333 | -1.263648688 |
| homeostatic | 9dpa | 96.31936043 | 30.00597033 | 63.16266538 | -1.683985253 |
| homeostatic | 9dpa | 57.12935097 | 46.77546026 | 51.95240561 | -0.28711122 |
| homeostatic | 9dpa | 398.0868256 | 448.25471 | 423.1707678 | 0.169311681 |
| homeostatic | 9dpa | 203.0815654 | 124.5465479 | 163.8140567 | -0.704860499 |
| homeostatic | 9dpa | 3192.705487 | 3351.337965 | 3272.021726 | 0.069271321 |
| homeostatic | 9dpa | 13.10794731 | 27.22699024 | 20.16746877 | 1.052086886 |
| homeostatic | 9dpa | 23.92637864 | 73.9948948 | 48.96063672 | 1.629780775 |
| homeostatic | 9dpa | 1409.559098 | 1491.84571 | 1450.702404 | 0.082246498 |
| homeostatic | 9dpa | 50.99009031 | 20.80198096 | 35.89603564 | -1.291964379 |
| homeostatic | 9dpa | 15074.9957 | 13944.25452 | 14509.62511 | -0.112461107 |
| homeostatic | 9dpa | 206.0348064 | 192.9113403 | 199.4730734 | -0.103069788 |
| homeostatic | 9dpa | 551.3929633 | 647.2770542 | 599.3350088 | 0.231664615 |
| homeostatic | 9dpa | 22.23976205 | 34.57375268 | 28.40675736 | 0.632594775 |
| homeostatic | 9dpa | 10.29390709 | 42.30121851 | 26.2975628 | 2.040665904 |
| homeostatic | 9dpa | 29.78650104 | 24.23823488 | 27.01236796 | -0.314188738 |
| homeostatic | 9dpa | 41.33091733 | 46.89573018 | 44.11332375 | 0.188236588 |
| homeostatic | 9dpa | 58.92345649 | 42.33129609 | 50.62737629 | -0.485405205 |
| homeostatic | 9dpa | 68.92976319 | 117.3366866 | 93.13322491 | 0.766043655 |
| homeostatic | 9dpa | 100.7977865 | 115.4997622 | 108.1487744 | 0.196494203 |
| homeostatic | 9dpa | 29.14095402 | 14.98782297 | 22.06438849 | -0.954737317 |
| homeostatic | 9dpa | 43.17939901 | 26.83129853 | 35.00534877 | -0.683083261 |
| homeostatic | 9dpa | 114.4764538 | 101.7104996 | 108.0934767 | -0.168534578 |
| homeostatic | 9dpa | 46.65488954 | 14.64702214 | 30.65095584 | -1.670758507 |
| homeostatic | 9dpa | 115.4423171 | 191.7457136 | 153.5940154 | 0.732436092 |
| homeostatic | 9dpa | 299.5684407 | 259.1710993 | 279.36977 | -0.207283232 |
| homeostatic | 9dpa | 183.2663198 | 163.5657013 | 173.4160105 | -0.16334025 |
| homeostatic | 9dpa | 54.7392022 | 64.01754523 | 59.37837372 | 0.233890595 |
| homeostatic | 9dpa | 3778.45236 | 3981.328476 | 3879.890418 | 0.075803913 |
| homeostatic | 9dpa | 1031.730659 | 1070.45734 | 1051.093999 | 0.052612688 |

| | | | | | |
|---|---|---|---|---|---|
| homeostatic | 9dpa | 8.574431124 | 26.77740307 | 17.6759171 | 1.643685027 |
| homeostatic | 9dpa | 1078.518023 | 1314.213833 | 1196.365928 | 0.284681434 |
| homeostatic | 9dpa | 35.47032918 | 31.57237176 | 33.52135047 | -0.165691551 |
| homeostatic | 9dpa | 31.14946667 | 47.77446437 | 39.46196552 | 0.617943931 |
| homeostatic | 9dpa | 121.9520096 | 92.7717554 | 107.3618825 | -0.39686118 |
| homeostatic | 9dpa | 196.2734676 | 157.2348138 | 176.7541407 | -0.321362481 |
| homeostatic | 9dpa | 401.1762339 | 444.8785407 | 423.0273873 | 0.146496406 |
| homeostatic | 9dpa | 102.4089839 | 247.0038035 | 174.7063937 | 1.270486314 |
| homeostatic | 9dpa | 106.2101436 | 63.73801718 | 84.97408038 | -0.735727954 |
| homeostatic | 9dpa | 63.07176526 | 25.37657449 | 44.22416987 | -1.312698105 |
| homeostatic | 9dpa | 45.69578088 | 58.59548201 | 52.14563145 | 0.364302802 |
| homeostatic | 9dpa | 131.2337861 | 105.6368823 | 118.4353342 | -0.313984133 |
| homeostatic | 9dpa | 994.1257748 | 933.7266701 | 963.9262225 | -0.092525256 |
| homeostatic | 9dpa | 56.4253813 | 18.19935848 | 37.31236989 | -1.629092116 |
| homeostatic | 9dpa | 88.58704441 | 65.76685255 | 77.17694848 | -0.426975404 |
| homeostatic | 9dpa | 57.85069453 | 70.32100641 | 64.08585047 | 0.271893444 |
| homeostatic | 9dpa | 185.4703921 | 157.8644401 | 171.6674161 | -0.231934532 |
| homeostatic | 9dpa | 922.8553148 | 1001.792983 | 962.3241491 | 0.119842989 |
| homeostatic | 9dpa | 10.2895102 | 26.41923613 | 18.35437316 | 1.361554351 |
| homeostatic | 9dpa | 227.1859961 | 243.8716657 | 235.5288309 | 0.103641535 |
| homeostatic | 9dpa | 75.9561288 | 47.13147116 | 61.54379998 | -0.689650377 |
| homeostatic | 9dpa | 29.50982655 | 47.8868517 | 38.69833913 | 0.696294287 |
| homeostatic | 9dpa | 49.94712283 | 83.66421537 | 66.8056691 | 0.744564081 |
| homeostatic | 9dpa | 46.02565795 | 19.04140464 | 32.5335313 | -1.270402182 |
| homeostatic | 9dpa | 27.07426735 | 43.45694707 | 35.26560721 | 0.683025786 |
| homeostatic | 9dpa | 65.00680447 | 31.28370191 | 48.14525319 | -1.05894666 |
| homeostatic | 9dpa | 70.38702269 | 138.8318421 | 104.6094324 | 0.980406159 |
| homeostatic | 9dpa | 213.9323903 | 332.2319584 | 273.0821744 | 0.634161849 |
| homeostatic | 9dpa | 45.07062023 | 110.824405 | 77.9475126 | 1.298436549 |
| homeostatic | 9dpa | 1851.607119 | 1940.702653 | 1896.154886 | 0.068586382 |
| homeostatic | 9dpa | 27.33323033 | 13.836001 | 20.58461567 | -0.977385391 |
| homeostatic | 9dpa | 13.35425785 | 41.04684514 | 27.20055149 | 1.621576561 |
| homeostatic | 9dpa | 134.3541438 | 120.0362127 | 127.1951782 | -0.166968227 |
| homeostatic | 9dpa | 79.87221286 | 68.9858358 | 74.42902433 | -0.205389859 |
| homeostatic | 9dpa | 18.13366368 | 57.47059373 | 37.80212871 | 1.664755653 |
| homeostatic | 9dpa | 33.01673149 | 13.75172484 | 23.38422817 | -1.258882333 |
| homeostatic | 9dpa | 65.02608151 | 89.46584753 | 77.24596452 | 0.457696009 |
| homeostatic | 9dpa | 53.84157373 | 43.32889953 | 48.58523663 | -0.317577591 |
| homeostatic | 9dpa | 843.950292 | 812.4305645 | 828.1904283 | -0.054329405 |
| homeostatic | 9dpa | 73.88994531 | 59.69362892 | 66.79178712 | -0.30331734 |
| homeostatic | 9dpa | 148.1751138 | 175.4429559 | 161.8090349 | 0.244334625 |
| homeostatic | 9dpa | 32.40783535 | 27.83609268 | 30.12196402 | -0.216087693 |
| homeostatic | 9dpa | 14.55054979 | 44.95759232 | 29.75407105 | 1.627661582 |
| homeostatic | 9dpa | 28.37802681 | 21.23386559 | 24.8059462 | -0.422253142 |
| homeostatic | 9dpa | 71.19519055 | 44.0137222 | 57.60445637 | -0.693226015 |

| | | | | | |
|---|---|---|---|---|---|
| homeostatic | 9dpa | 45.41475096 | 22.26079335 | 33.83777215 | -1.02858806 |
| homeostatic | 9dpa | 241.6543429 | 218.2781658 | 229.9662543 | -0.151139846 |
| homeostatic | 9dpa | 9449.942115 | 9076.238678 | 9263.090397 | -0.058076262 |
| homeostatic | 9dpa | 64.42032951 | 103.6902364 | 84.05528294 | 0.686233168 |
| homeostatic | 9dpa | 14.44938963 | 24.59037643 | 19.51988303 | 0.759480673 |
| homeostatic | 9dpa | 135.3487781 | 107.5539427 | 121.4513604 | -0.333971046 |
| homeostatic | 9dpa | 88.39251991 | 182.9953405 | 135.6939302 | 1.050050215 |
| homeostatic | 9dpa | 137.4621316 | 99.7259834 | 118.5940575 | -0.460754164 |
| homeostatic | 9dpa | 34.08375927 | 108.5748683 | 71.32931379 | 1.671700004 |
| homeostatic | 9dpa | 3287.460766 | 3458.963386 | 3373.212076 | 0.072908241 |
| homeostatic | 9dpa | 185.2178131 | 238.3056896 | 211.7617513 | 0.361571954 |
| homeostatic | 9dpa | 161.9051655 | 189.6522286 | 175.778697 | 0.228313386 |
| homeostatic | 9dpa | 73.51985411 | 90.23759075 | 81.87872243 | 0.290861818 |
| homeostatic | 9dpa | 102.3206775 | 92.53940993 | 97.4300437 | -0.129934041 |
| homeostatic | 9dpa | 35.02736693 | 28.37489955 | 31.70113324 | -0.311150857 |
| homeostatic | 9dpa | 86.374968 | 21.20475712 | 53.78986256 | -2.024117244 |
| homeostatic | 9dpa | 441.0014024 | 408.9060946 | 424.9537485 | -0.1106518 |
| homeostatic | 9dpa | 41.26347726 | 33.08169444 | 37.17258585 | -0.328701127 |
| homeostatic | 9dpa | 92.20008857 | 55.82149784 | 74.01079321 | -0.725818 |
| homeostatic | 9dpa | 1065.53765 | 985.0068184 | 1025.272234 | -0.111736323 |
| homeostatic | 9dpa | 1233.328097 | 1294.259553 | 1263.793825 | 0.071416829 |
| homeostatic | 9dpa | 129.3079652 | 51.70165378 | 90.50480951 | -1.321742631 |
| homeostatic | 9dpa | 166.5987724 | 150.5446378 | 158.5717051 | -0.147735635 |
| homeostatic | 9dpa | 1186.385651 | 1355.103923 | 1270.744787 | 0.192012151 |
| homeostatic | 9dpa | 146.3468293 | 114.2589714 | 130.3029003 | -0.359879122 |
| homeostatic | 9dpa | 8610.276756 | 9106.734874 | 8858.505815 | 0.081101548 |
| homeostatic | 9dpa | 113.489841 | 107.0097938 | 110.2498174 | -0.084322685 |
| homeostatic | 9dpa | 133.1990623 | 64.30736937 | 98.75321583 | -1.051754294 |
| homeostatic | 9dpa | 41.21324091 | 62.02646038 | 51.61985065 | 0.589979114 |
| homeostatic | 9dpa | 199.581538 | 211.0361791 | 205.3088586 | 0.07076418 |
| homeostatic | 9dpa | 4706.064836 | 4996.04396 | 4851.054398 | 0.086710781 |
| homeostatic | 9dpa | 69.86666096 | 59.47767905 | 64.67217 | -0.222236015 |
| homeostatic | 9dpa | 21.25635397 | 5.175964338 | 13.21615915 | -2.030006536 |
| homeostatic | 9dpa | 50.89178318 | 32.36115349 | 41.62646833 | -0.64765595 |
| homeostatic | 9dpa | 156.6568337 | 183.9599388 | 170.3083862 | 0.230763788 |
| homeostatic | 9dpa | 1070.975169 | 1140.98134 | 1105.978255 | 0.090168392 |
| homeostatic | 9dpa | 1819.746593 | 2325.052653 | 2072.399623 | 0.353410741 |
| homeostatic | 9dpa | 48.00113444 | 52.92243323 | 50.46178384 | 0.127263906 |
| homeostatic | 9dpa | 639.9396853 | 669.0132494 | 654.4764674 | 0.064174286 |
| homeostatic | 9dpa | 15.07331051 | 37.19283145 | 26.13307098 | 1.304452006 |
| homeostatic | 9dpa | 31.73764447 | 7.795967814 | 19.76680614 | -2.02537881 |
| homeostatic | 9dpa | 3404.45836 | 3105.108434 | 3254.783397 | -0.132539723 |
| homeostatic | 9dpa | 168.7077407 | 138.798081 | 153.7529108 | -0.282178903 |
| homeostatic | 9dpa | 75.5387418 | 117.027686 | 96.28321392 | 0.631190989 |
| homeostatic | 9dpa | 99.9289364 | 50.65103293 | 75.28998467 | -0.978916075 |

| | | | | | |
|---|---|---|---|---|---|
| homeostatic | 9dpa | 6638.966324 | 7297.972441 | 6968.469383 | 0.136353214 |
| homeostatic | 9dpa | 112.9804078 | 90.390585 | 101.6854964 | -0.325768909 |
| homeostatic | 9dpa | 262.6494052 | 282.5711298 | 272.6102675 | 0.102883073 |
| homeostatic | 9dpa | 33.88539766 | 42.38878095 | 38.13708931 | 0.314624441 |
| homeostatic | 9dpa | 1824.013756 | 1962.967068 | 1893.490412 | 0.105177573 |
| homeostatic | 9dpa | 269.6365248 | 340.6335244 | 305.1350246 | 0.337081478 |
| homeostatic | 9dpa | 212.2623696 | 225.54177 | 218.9020698 | 0.077332119 |
| homeostatic | 9dpa | 50.25189497 | 45.42026544 | 47.83608021 | -0.139470953 |
| homeostatic | 9dpa | 24.24942178 | 35.3187995 | 29.78411064 | 0.547185402 |
| homeostatic | 9dpa | 43.95681184 | 34.25782217 | 39.107317 | -0.358453912 |
| homeostatic | 9dpa | 98047.71624 | 107114.5735 | 102581.1449 | 0.127602885 |
| homeostatic | 9dpa | 82.35773273 | 73.47290226 | 77.91531749 | -0.166214883 |
| homeostatic | 9dpa | 6.990474421 | 28.50106036 | 17.74576739 | 2.024621085 |
| homeostatic | 9dpa | 889.0318526 | 809.6490764 | 849.3404645 | -0.13483868 |
| homeostatic | 9dpa | 365.6843363 | 390.8878515 | 378.2860939 | 0.09428118 |
| homeostatic | 9dpa | 25.57908026 | 34.51933044 | 30.04920535 | 0.441151953 |
| homeostatic | 9dpa | 31.87364825 | 25.39301466 | 28.63333146 | -0.311202393 |
| homeostatic | 9dpa | 88.82711676 | 109.0407365 | 98.93392661 | 0.294476208 |
| homeostatic | 9dpa | 58.85429288 | 64.61699977 | 61.73564632 | 0.148242677 |
| homeostatic | 9dpa | 47.41346853 | 34.70695723 | 41.06021288 | -0.45399002 |
| homeostatic | 9dpa | 55.10340959 | 92.44218384 | 73.77279671 | 0.748070815 |
| homeostatic | 9dpa | 179.845386 | 149.8500088 | 164.8476974 | -0.261948835 |
| homeostatic | 9dpa | 64.14756733 | 71.10141713 | 67.62449223 | 0.143768314 |
| homeostatic | 9dpa | 58.11684468 | 43.97501862 | 51.04593165 | -0.410336665 |
| homeostatic | 9dpa | 49.53903786 | 39.57509983 | 44.55706884 | -0.315739527 |
| homeostatic | 9dpa | 1393.021764 | 1512.620646 | 1452.821205 | 0.118425318 |
| homeostatic | 9dpa | 101.1156654 | 94.62630561 | 97.87098553 | -0.094985608 |
| homeostatic | 9dpa | 37.73168186 | 34.0177538 | 35.87471783 | -0.171825245 |
| homeostatic | 9dpa | 15.16504289 | 24.81886161 | 19.99195225 | 0.704637394 |
| homeostatic | 9dpa | 47.86974515 | 19.93576977 | 33.90275746 | -1.263917702 |
| homeostatic | 9dpa | 142.2051208 | 111.4729255 | 126.8390232 | -0.351854834 |
| homeostatic | 9dpa | 31.60816077 | 38.17433008 | 34.89124542 | 0.28017426 |
| homeostatic | 9dpa | 56.14602135 | 35.4247238 | 45.78537257 | -0.661867336 |
| homeostatic | 9dpa | 129.9801962 | 211.5894812 | 170.7848387 | 0.702736808 |
| homeostatic | 9dpa | 52.87710114 | 67.17296771 | 60.02503442 | 0.342245484 |
| homeostatic | 9dpa | 186.2041643 | 162.7687775 | 174.4864709 | -0.194468281 |
| homeostatic | 9dpa | 129.511532 | 50.61222477 | 90.06187839 | -1.353786479 |
| homeostatic | 9dpa | 54.34663043 | 39.83630114 | 47.09146579 | -0.447975962 |
| homeostatic | 9dpa | 23.90291254 | 58.4910442 | 41.19697837 | 1.288920903 |
| homeostatic | 9dpa | 482.8768123 | 460.5826156 | 471.7297139 | -0.071989185 |
| homeostatic | 9dpa | 102.8383345 | 82.54910821 | 92.69372137 | -0.319342697 |
| homeostatic | 9dpa | 19.28532623 | 25.07914388 | 22.18223506 | 0.396231179 |
| homeostatic | 9dpa | 108.0169107 | 72.80328552 | 90.4100981 | -0.567905057 |
| homeostatic | 9dpa | 67.60840071 | 16.69665915 | 42.15252993 | -2.015227985 |
| homeostatic | 9dpa | 25.94716014 | 33.39310134 | 29.67013074 | 0.356361172 |

| | | | | | |
|---|---|---|---|---|---|
| homeostatic | 9dpa | 24.89336024 | 12.67858959 | 18.78597492 | -0.979095372 |
| homeostatic | 9dpa | 144.490419 | 163.3817357 | 153.9360773 | 0.179161053 |
| homeostatic | 9dpa | 25.63103669 | 18.82158343 | 22.22631006 | -0.450138675 |
| homeostatic | 9dpa | 134.3740069 | 167.9228393 | 151.1484231 | 0.32042197 |
| homeostatic | 9dpa | 64.65362857 | 51.15705311 | 57.90534084 | -0.326629014 |
| homeostatic | 9dpa | 77.68754527 | 86.00320621 | 81.84537574 | 0.145336665 |
| homeostatic | 9dpa | 3444.350983 | 3334.189959 | 3389.270471 | -0.04594591 |
| homeostatic | 9dpa | 16.46344143 | 25.53896092 | 21.00120117 | 0.63656445 |
| homeostatic | 9dpa | 1070.8967 | 1162.891962 | 1116.894331 | 0.119366282 |
| homeostatic | 9dpa | 35.46010845 | 23.38218494 | 29.4211467 | -0.593780826 |
| homeostatic | 9dpa | 20.58364706 | 27.89378947 | 24.23871826 | 0.436303178 |
| homeostatic | 9dpa | 56.03422264 | 50.0018068 | 53.01801472 | -0.147123026 |
| homeostatic | 9dpa | 19.59830602 | 31.78052 | 25.68941301 | 0.695315967 |
| homeostatic | 9dpa | 18.08389083 | 72.96934999 | 45.52662041 | 2.013089055 |
| homeostatic | 9dpa | 168.7507179 | 156.0269963 | 162.3888571 | -0.114547121 |
| homeostatic | 9dpa | 203.5937305 | 165.0869029 | 184.3403167 | -0.300068655 |
| homeostatic | 9dpa | 58.38537485 | 14.46711397 | 36.42624441 | -2.01331177 |
| homeostatic | 9dpa | 33.10743091 | 102.5303306 | 67.81888074 | 1.631260414 |
| homeostatic | 9dpa | 86.13484789 | 52.62252986 | 69.37868887 | -0.714240538 |
| homeostatic | 9dpa | 83.56896822 | 107.4188271 | 95.49389767 | 0.360851978 |
| homeostatic | 9dpa | 39.22847463 | 19.58240804 | 29.40544134 | -1.003970059 |
| homeostatic | 9dpa | 354.5661054 | 322.7979667 | 338.6820361 | -0.133237416 |
| homeostatic | 9dpa | 109.8561846 | 99.57743812 | 104.7168114 | -0.145819729 |
| homeostatic | 9dpa | 327.8427522 | 404.4344576 | 366.1386049 | 0.304160348 |
| homeostatic | 9dpa | 230.3057263 | 101.6571562 | 165.9814412 | -1.179757084 |
| homeostatic | 9dpa | 9.873587355 | 39.93219839 | 24.90289287 | 2.015200388 |
| homeostatic | 9dpa | 56.29886837 | 226.6232451 | 141.4610567 | 2.009158789 |
| homeostatic | 9dpa | 37.09022818 | 11.91833011 | 24.50427915 | -1.642715263 |
| homeostatic | 9dpa | 139.8735181 | 56.37521082 | 98.12436446 | -1.312149214 |
| homeostatic | 9dpa | 33.1134469 | 37.25684417 | 35.18514554 | 0.158203312 |
| homeostatic | 9dpa | 2162.683825 | 1374.49203 | 1768.587927 | -0.654042437 |
| homeostatic | 9dpa | 28.11259561 | 22.18413213 | 25.14836387 | -0.354117667 |
| homeostatic | 9dpa | 1369.290752 | 1449.745378 | 1409.518065 | 0.082028898 |
| homeostatic | 9dpa | 32.83410891 | 36.8063875 | 34.8202482 | 0.162222332 |
| homeostatic | 9dpa | 319.2586371 | 388.4532277 | 353.8559324 | 0.283400309 |
| homeostatic | 9dpa | 36.12817597 | 20.66630376 | 28.39723986 | -0.803943918 |
| homeostatic | 9dpa | 389.5445945 | 329.321685 | 359.4331397 | -0.24391213 |
| homeostatic | 9dpa | 24.71082602 | 9.895118428 | 17.30297222 | -1.318247219 |
| homeostatic | 9dpa | 71.48294572 | 141.7637081 | 106.6233269 | 0.987766693 |
| homeostatic | 9dpa | 590.1542027 | 637.1591137 | 613.6566582 | 0.108147571 |
| homeostatic | 9dpa | 35.9600751 | 41.0770974 | 38.51858625 | 0.208033121 |
| homeostatic | 9dpa | 17.59907954 | 34.37383953 | 25.98645954 | 0.962225696 |
| homeostatic | 9dpa | 27.12461161 | 33.03334542 | 30.07897852 | 0.274578527 |
| homeostatic | 9dpa | 8.834262371 | 27.86484794 | 18.34955515 | 1.657659346 |
| homeostatic | 9dpa | 630.2431046 | 603.1038194 | 616.673462 | -0.06448619 |

| | | | | | |
|---|---|---|---|---|---|
| homeostatic | 9dpa | 55.39271728 | 27.64105194 | 41.51688461 | -0.999552772 |
| homeostatic | 9dpa | 31.51679652 | 27.21154165 | 29.36416909 | -0.203839332 |
| homeostatic | 9dpa | 44.14509584 | 18.15484022 | 31.14996803 | -1.284729904 |
| homeostatic | 9dpa | 31.63249076 | 41.39286199 | 36.51267638 | 0.378659972 |
| homeostatic | 9dpa | 118.1215927 | 107.8057077 | 112.9636502 | -0.126411955 |
| homeostatic | 9dpa | 1261.765791 | 1144.667339 | 1203.216565 | -0.140585217 |
| homeostatic | 9dpa | 26.26317391 | 84.82401534 | 55.54359462 | 1.69097844 |
| homeostatic | 9dpa | 69.12966108 | 50.24308518 | 59.68637313 | -0.466816805 |
| homeostatic | 9dpa | 27.09889581 | 17.60729937 | 22.35309759 | -0.623781674 |
| homeostatic | 9dpa | 53.2542641 | 39.65425164 | 46.45425787 | -0.422024496 |
| homeostatic | 9dpa | 923.5764474 | 819.2302491 | 871.4033483 | -0.1727482 |
| homeostatic | 9dpa | 1775.701148 | 1446.898332 | 1611.29974 | -0.295396469 |
| homeostatic | 9dpa | 25.15255655 | 30.46502789 | 27.80879222 | 0.272994392 |
| homeostatic | 9dpa | 12.79783044 | 39.31078918 | 26.05430981 | 1.62035887 |
| homeostatic | 9dpa | 37.23078662 | 11.91833011 | 24.57455837 | -1.648206834 |
| homeostatic | 9dpa | 109.2503225 | 94.65848945 | 101.954406 | -0.215030745 |
| homeostatic | 9dpa | 28.48065295 | 21.68563299 | 25.08314297 | -0.385897778 |
| homeostatic | 9dpa | 44.20635118 | 59.46830437 | 51.83732778 | 0.432624289 |
| homeostatic | 9dpa | 291.0507907 | 324.3919957 | 307.7213932 | 0.15872241 |
| homeostatic | 9dpa | 1014.83388 | 938.1235855 | 976.4787325 | -0.113571006 |
| homeostatic | 9dpa | 83.04546364 | 105.5388199 | 94.29214175 | 0.340913795 |
| homeostatic | 9dpa | 68.41419735 | 21.70964581 | 45.06192158 | -1.656541405 |
| homeostatic | 9dpa | 55.73402784 | 17.95435012 | 36.84418898 | -1.634260868 |
| homeostatic | 9dpa | 42.79523598 | 13.95949594 | 28.37736596 | -1.617117106 |
| homeostatic | 9dpa | 2497.254803 | 2419.398883 | 2458.326843 | -0.045378657 |
| homeostatic | 9dpa | 145.9312363 | 90.97984391 | 118.4555401 | -0.680501204 |
| homeostatic | 9dpa | 67.04453591 | 85.31955529 | 76.1820456 | 0.34850164 |
| homeostatic | 9dpa | 128.8181282 | 112.8354599 | 120.826794 | -0.196945886 |
| homeostatic | 9dpa | 134.4272773 | 144.1481067 | 139.287692 | 0.102551845 |
| homeostatic | 9dpa | 40.88610901 | 29.74554307 | 35.31582604 | -0.459717735 |
| homeostatic | 9dpa | 33.54634685 | 45.95077203 | 39.74855944 | 0.448379801 |
| homeostatic | 9dpa | 26.44219345 | 45.43413211 | 35.93816278 | 0.784188474 |
| homeostatic | 9dpa | 20.29201291 | 48.60612886 | 34.44907089 | 1.262453374 |
| homeostatic | 9dpa | 46.33434329 | 39.99318467 | 43.16376398 | -0.210102526 |
| homeostatic | 9dpa | 160.9606186 | 178.5612087 | 169.7609136 | 0.143212547 |
| homeostatic | 9dpa | 2092.412506 | 2176.840387 | 2134.626447 | 0.057556285 |
| homeostatic | 9dpa | 29.89023198 | 37.40677067 | 33.64850133 | 0.322816413 |
| homeostatic | 9dpa | 54.32806894 | 77.92347608 | 66.12577251 | 0.516262212 |
| homeostatic | 9dpa | 15.25770804 | 30.82874427 | 23.04322616 | 1.0191911 |
| homeostatic | 9dpa | 70.66025519 | 92.99708581 | 81.8286705 | 0.393744541 |
| homeostatic | 9dpa | 55.31204803 | 47.84669153 | 51.57936978 | -0.210676292 |
| homeostatic | 9dpa | 36.79465516 | 57.95459658 | 47.37462587 | 0.657786577 |
| homeostatic | 9dpa | 294.2990215 | 305.1750348 | 299.7370281 | 0.05331223 |
| homeostatic | 9dpa | 758.7149935 | 862.8774687 | 810.7962311 | 0.187102196 |
| homeostatic | 9dpa | 238.0950089 | 225.3239284 | 231.7094686 | -0.07719735 |

| | | | | | |
|---|---|---|---|---|---|
| homeostatic | 9dpa | 35.09881633 | 8.740933609 | 21.91987497 | -2.005593418 |
| homeostatic | 9dpa | 56.00378669 | 88.84837849 | 72.42608259 | 0.665036705 |
| homeostatic | 9dpa | 16.08539096 | 64.43773359 | 40.26156228 | 2.002413812 |
| homeostatic | 9dpa | 11.04945957 | 44.38562303 | 27.7175413 | 2.004191513 |
| homeostatic | 9dpa | 24.00537884 | 38.82458375 | 31.41498129 | 0.688809818 |
| homeostatic | 9dpa | 228.5409318 | 206.9870241 | 217.7639779 | -0.138802705 |
| homeostatic | 9dpa | 3007.466351 | 2897.906729 | 2952.68654 | -0.053617934 |
| homeostatic | 9dpa | 46.9763273 | 60.27549906 | 53.62591318 | 0.360119107 |
| homeostatic | 9dpa | 85.2675564 | 71.897203 | 78.5823797 | -0.242180804 |
| homeostatic | 9dpa | 107.2259853 | 85.70786635 | 96.46692584 | -0.318082622 |
| homeostatic | 9dpa | 24.42413714 | 97.66795892 | 61.04604803 | 1.999554124 |
| homeostatic | 9dpa | 38.02880464 | 91.93993962 | 64.98437213 | 1.273251761 |
| homeostatic | 9dpa | 314.633828 | 298.4288916 | 306.5313598 | -0.077304562 |
| homeostatic | 9dpa | 1727.042618 | 1635.989193 | 1681.515906 | -0.078162915 |
| homeostatic | 9dpa | 617.1133645 | 709.9668751 | 663.5401198 | 0.2015575 |
| homeostatic | 9dpa | 24.00273829 | 48.27614216 | 36.13944022 | 1.006009868 |
| homeostatic | 9dpa | 8.314599878 | 25.75517927 | 17.03488957 | 1.630808279 |
| homeostatic | 9dpa | 322.8984107 | 387.5654125 | 355.2319116 | 0.262345181 |
| homeostatic | 9dpa | 81.80936931 | 26.12969559 | 53.96953245 | -1.647383348 |
| homeostatic | 9dpa | 43.99954719 | 27.74562251 | 35.87258485 | -0.671101266 |
| homeostatic | 9dpa | 84.55219292 | 91.9434154 | 88.24780416 | 0.11362711 |
| homeostatic | 9dpa | 437.8240353 | 395.6289703 | 416.7265028 | -0.143217034 |
| homeostatic | 9dpa | 61.21744249 | 25.04818098 | 43.13281174 | -1.291843273 |
| homeostatic | 9dpa | 28.03356168 | 16.52905066 | 22.28130617 | -0.765851529 |
| homeostatic | 9dpa | 67.83587167 | 60.27516452 | 64.05551809 | -0.175048616 |
| homeostatic | 9dpa | 6248.050225 | 6737.753075 | 6492.90165 | 0.109012548 |
| homeostatic | 9dpa | 36.69245714 | 47.50391516 | 42.09818615 | 0.368064108 |
| homeostatic | 9dpa | 23.02667078 | 54.74267575 | 38.88467327 | 1.248781254 |
| homeostatic | 9dpa | 30.05810649 | 36.60077811 | 33.3294423 | 0.280138508 |
| homeostatic | 9dpa | 169.866633 | 146.896827 | 158.38173 | -0.204200328 |
| homeostatic | 9dpa | 20.78402287 | 50.46923102 | 35.62662695 | 1.280610359 |
| homeostatic | 9dpa | 157.182452 | 145.6350164 | 151.4087342 | -0.118476537 |
| homeostatic | 9dpa | 232.4385372 | 211.1863237 | 221.8124305 | -0.138283578 |
| homeostatic | 9dpa | 326.2400734 | 373.6894497 | 349.9647615 | 0.194260358 |
| homeostatic | 9dpa | 18.99687513 | 29.67695073 | 24.33691293 | 0.646393931 |
| homeostatic | 9dpa | 279.8402671 | 294.5023115 | 287.1712893 | 0.071187207 |
| homeostatic | 9dpa | 42.34598633 | 53.53405657 | 47.94002145 | 0.338790697 |
| homeostatic | 9dpa | 12451.52817 | 13223.25276 | 12837.39047 | 0.086771009 |
| homeostatic | 9dpa | 28.68524139 | 14.92168374 | 21.80346257 | -0.937236959 |
| homeostatic | 9dpa | 26.88101886 | 21.79266414 | 24.3368415 | -0.289408821 |
| homeostatic | 9dpa | 38.60490247 | 49.10569797 | 43.85530022 | 0.351456676 |
| homeostatic | 9dpa | 28.86389438 | 87.76396045 | 58.31392742 | 1.603162574 |
| homeostatic | 9dpa | 70.61687106 | 45.50069657 | 58.05878382 | -0.63113418 |
| homeostatic | 9dpa | 34.16836255 | 51.96777593 | 43.06806924 | 0.60504067 |
| homeostatic | 9dpa | 88.28943109 | 28.58521532 | 58.4373232 | -1.62686218 |

| | | | | | |
|---|---|---|---|---|---|
| homeostatic | 9dpa | 151.849074 | 132.4227427 | 142.1359083 | -0.1966693 |
| homeostatic | 9dpa | 3038.171207 | 2815.741934 | 2926.956571 | -0.109051344 |
| homeostatic | 9dpa | 59.79498133 | 68.64525114 | 64.22011624 | 0.193812351 |
| homeostatic | 9dpa | 626.2740041 | 530.6841098 | 578.479057 | -0.238795204 |
| homeostatic | 9dpa | 130.1957616 | 143.7363603 | 136.9660609 | 0.14383791 |
| homeostatic | 9dpa | 86.07244201 | 76.27649496 | 81.17446848 | -0.176701847 |
| homeostatic | 9dpa | 2930.044305 | 3033.318957 | 2981.681631 | 0.050590751 |
| homeostatic | 9dpa | 99.44452096 | 76.37737086 | 87.91094591 | -0.383092724 |
| homeostatic | 9dpa | 162.3770582 | 175.7339471 | 169.0555026 | 0.1207563 |
| homeostatic | 9dpa | 45.46147021 | 38.75646275 | 42.10896648 | -0.229265935 |
| homeostatic | 9dpa | 115.8422276 | 195.5651703 | 155.703699 | 0.754785686 |
| homeostatic | 9dpa | 112.8790987 | 98.14545676 | 105.5122777 | -0.196691358 |
| homeostatic | 9dpa | 56.57907632 | 47.19859391 | 51.88883511 | -0.253475302 |
| homeostatic | 9dpa | 156.4498714 | 295.6013113 | 226.0255913 | 0.918230177 |
| homeostatic | 9dpa | 30.01807138 | 36.66217337 | 33.34012237 | 0.270704582 |
| homeostatic | 9dpa | 57.51009524 | 14.46711397 | 35.98860461 | -1.991643583 |
| homeostatic | 9dpa | 78.31171694 | 47.4371119 | 62.87441442 | -0.721544496 |
| homeostatic | 9dpa | 1295.445485 | 1254.584021 | 1275.014753 | -0.048093609 |
| homeostatic | 9dpa | 21.663887 | 26.95176408 | 24.30782554 | 0.323013847 |
| homeostatic | 9dpa | 22.91369674 | 31.7222366 | 27.31796667 | 0.464548318 |
| homeostatic | 9dpa | 78.63696517 | 63.25113529 | 70.94405023 | -0.315910508 |
| homeostatic | 9dpa | 146.210585 | 134.9784821 | 140.5945335 | -0.118174662 |
| homeostatic | 9dpa | 84.64597865 | 73.54215223 | 79.09406544 | -0.203220138 |
| homeostatic | 9dpa | 15.33004353 | 60.88978587 | 38.1099147 | 1.990012047 |
| homeostatic | 9dpa | 81.64934821 | 26.69528373 | 54.17231597 | -1.612860926 |
| homeostatic | 9dpa | 40.18012609 | 96.95714899 | 68.56863754 | 1.270577124 |
| homeostatic | 9dpa | 86.14635239 | 113.1579884 | 99.65217037 | 0.395160346 |
| homeostatic | 9dpa | 347.4650213 | 268.0995289 | 307.7822751 | -0.374569475 |
| homeostatic | 9dpa | 157.137064 | 167.8644193 | 162.5007417 | 0.092730077 |
| homeostatic | 9dpa | 58.37507943 | 87.01946899 | 72.69727421 | 0.572981819 |
| homeostatic | 9dpa | 174.6004799 | 156.8474327 | 165.7239563 | -0.155673735 |
| homeostatic | 9dpa | 54.92009606 | 33.91605505 | 44.41807556 | -0.693977446 |
| homeostatic | 9dpa | 1386.642482 | 1428.549801 | 1407.596141 | 0.04373671 |
| homeostatic | 9dpa | 156.4140752 | 185.5869313 | 171.0005032 | 0.247968869 |
| homeostatic | 9dpa | 16.14334455 | 24.3603027 | 20.25182362 | 0.58921685 |
| homeostatic | 9dpa | 82.55616163 | 114.62944 | 98.59280082 | 0.47439993 |
| homeostatic | 9dpa | 430.2303189 | 490.4592537 | 460.3447863 | 0.188439807 |
| homeostatic | 9dpa | 426.4088334 | 467.9171408 | 447.1629871 | 0.131902928 |
| homeostatic | 9dpa | 44.7916646 | 75.01381857 | 59.90274158 | 0.742918483 |
| homeostatic | 9dpa | 10.91291234 | 43.37481761 | 27.14386497 | 1.990224293 |
| homeostatic | 9dpa | 10.91291234 | 43.37481761 | 27.14386497 | 1.990224293 |
| homeostatic | 9dpa | 10.91291234 | 43.37481761 | 27.14386497 | 1.990224293 |
| homeostatic | 9dpa | 10.91291234 | 43.37481761 | 27.14386497 | 1.990224293 |
| homeostatic | 9dpa | 57.80027779 | 78.10652495 | 67.95340137 | 0.43416005 |
| homeostatic | 9dpa | 35.72366008 | 31.88139926 | 33.80252967 | -0.185922261 |

| | | | | | |
|---|---|---|---|---|---|
| homeostatic | 9dpa | 45.17603479 | 23.58374306 | 34.37988893 | -0.934967805 |
| homeostatic | 9dpa | 432.0908628 | 397.8791107 | 414.9849868 | -0.121619464 |
| homeostatic | 9dpa | 83.61306711 | 76.77379952 | 80.19343331 | -0.121160818 |
| homeostatic | 9dpa | 200.7815176 | 234.7949477 | 217.7882326 | 0.227307796 |
| homeostatic | 9dpa | 27.2116177 | 8.849229351 | 18.03042353 | -1.613392693 |
| homeostatic | 9dpa | 28.19033854 | 7.087243467 | 17.638791 | -1.991944692 |
| homeostatic | 9dpa | 290.9740569 | 304.2786287 | 297.6263428 | 0.070348762 |
| homeostatic | 9dpa | 131.2099846 | 81.79201176 | 106.5009982 | -0.680384916 |
| homeostatic | 9dpa | 16.03883691 | 4.895330239 | 10.46708357 | -1.705049366 |
| homeostatic | 9dpa | 56.79363564 | 136.5941121 | 96.69387385 | 1.266331224 |
| homeostatic | 9dpa | 48.7918524 | 54.53967822 | 51.66576531 | 0.177742967 |
| homeostatic | 9dpa | 91.63612378 | 151.4020294 | 121.5190766 | 0.723653194 |
| homeostatic | 9dpa | 202.1426724 | 166.7209134 | 184.4317929 | -0.277576307 |
| homeostatic | 9dpa | 44.74009919 | 14.46711397 | 29.60360658 | -1.62961402 |
| homeostatic | 9dpa | 52.08570033 | 60.99659474 | 56.54114753 | 0.233998091 |
| homeostatic | 9dpa | 30.83298033 | 55.69104641 | 43.26201337 | 0.855583878 |
| homeostatic | 9dpa | 106.7304366 | 132.1050448 | 119.4177407 | 0.309243164 |
| homeostatic | 9dpa | 48.5572865 | 30.46897207 | 39.51312928 | -0.67377928 |
| homeostatic | 9dpa | 196.4657686 | 247.8318361 | 222.1488024 | 0.335146912 |
| homeostatic | 9dpa | 34.79229244 | 17.69895365 | 26.24562305 | -0.969108977 |
| homeostatic | 9dpa | 80.41914342 | 64.61806621 | 72.51860481 | -0.314935187 |
| homeostatic | 9dpa | 3773.053492 | 3078.453629 | 3425.75356 | -0.29348801 |
| homeostatic | 9dpa | 567.5362512 | 536.7281643 | 552.1322078 | -0.081915444 |
| homeostatic | 9dpa | 49.25996998 | 80.63330168 | 64.94663583 | 0.712225343 |
| homeostatic | 9dpa | 904.3247365 | 968.2615282 | 936.2931323 | 0.099816319 |
| homeostatic | 9dpa | 17.58893564 | 53.2119087 | 35.40042217 | 1.595396721 |
| homeostatic | 9dpa | 20.76182967 | 29.77255856 | 25.26719411 | 0.519942826 |
| homeostatic | 9dpa | 65.2828435 | 16.49758611 | 40.8902148 | -1.984974102 |
| homeostatic | 9dpa | 557.311259 | 620.3064505 | 588.8088547 | 0.153854968 |
| homeostatic | 9dpa | 32.24641569 | 61.43179439 | 46.83910504 | 0.930050298 |
| homeostatic | 9dpa | 53.05972638 | 42.22812169 | 47.64392404 | -0.321482625 |
| homeostatic | 9dpa | 17.81310759 | 42.1891384 | 30.00112299 | 1.244317751 |
| homeostatic | 9dpa | 99.66949447 | 50.53839621 | 75.10394534 | -0.981715837 |
| homeostatic | 9dpa | 77.21537927 | 70.99306336 | 74.10422131 | -0.122736639 |
| homeostatic | 9dpa | 85.58187624 | 71.13684845 | 78.35936234 | -0.264724202 |
| homeostatic | 9dpa | 33.82806188 | 24.79892835 | 29.31349511 | -0.432476895 |
| homeostatic | 9dpa | 157.3741466 | 138.578422 | 147.9762843 | -0.180359105 |
| homeostatic | 9dpa | 24.41563538 | 40.48570014 | 32.45066776 | 0.727694446 |
| homeostatic | 9dpa | 95.5663606 | 124.5536862 | 110.0600234 | 0.379412295 |
| homeostatic | 9dpa | 219.6276452 | 180.4835059 | 200.0555755 | -0.279833184 |
| homeostatic | 9dpa | 21.44272802 | 35.45441052 | 28.44856927 | 0.723515305 |
| homeostatic | 9dpa | 66.67207194 | 21.88704991 | 44.27956093 | -1.606410731 |
| homeostatic | 9dpa | 146.507659 | 93.233022 | 119.8703405 | -0.652330835 |
| homeostatic | 9dpa | 23.49344406 | 16.64479995 | 20.06912201 | -0.488918797 |
| homeostatic | 9dpa | 33.74913497 | 22.46523699 | 28.10718598 | -0.579678351 |

| | | | | | |
|---|---|---|---|---|---|
| homeostatic | 9dpa | 117.3958406 | 72.98866418 | 95.19225237 | -0.684717278 |
| homeostatic | 9dpa | 19.70109694 | 26.27066248 | 22.98587971 | 0.413697259 |
| homeostatic | 9dpa | 36.41281601 | 44.11872874 | 40.26577238 | 0.259228293 |
| homeostatic | 9dpa | 115.0765179 | 100.3151302 | 107.6958241 | -0.195850738 |
| homeostatic | 9dpa | 29.19952259 | 34.73677762 | 31.9681501 | 0.252547313 |
| homeostatic | 9dpa | 43.99552173 | 34.48821303 | 39.24186738 | -0.336378443 |
| homeostatic | 9dpa | 292.5731123 | 329.1714155 | 310.8722639 | 0.171812349 |
| homeostatic | 9dpa | 658.8956863 | 606.7467093 | 632.8211978 | -0.117962024 |
| homeostatic | 9dpa | 148.2232418 | 134.3101662 | 141.266704 | -0.146985333 |
| homeostatic | 9dpa | 101.2811314 | 87.38099734 | 94.33106438 | -0.220404849 |
| homeostatic | 9dpa | 75.6977646 | 55.45417165 | 65.57596813 | -0.454016795 |
| homeostatic | 9dpa | 66.58909863 | 55.1066728 | 60.84788571 | -0.269742179 |
| homeostatic | 9dpa | 84.01995803 | 76.33908298 | 80.1795205 | -0.146010365 |
| homeostatic | 9dpa | 92.15872366 | 113.5808314 | 102.8697775 | 0.300339637 |
| homeostatic | 9dpa | 20.77696013 | 50.35624954 | 35.56660483 | 1.276794591 |
| homeostatic | 9dpa | 94.49401329 | 86.41128454 | 90.45264892 | -0.121348062 |
| homeostatic | 9dpa | 60.99676409 | 124.705804 | 92.85128404 | 1.031042433 |
| homeostatic | 9dpa | 87.16557802 | 93.65452732 | 90.41005267 | 0.09762686 |
| homeostatic | 9dpa | 192769.3129 | 204354.9203 | 198562.1166 | 0.0842057 |
| homeostatic | 9dpa | 83.35195121 | 52.88633788 | 68.11914454 | -0.656327704 |
| homeostatic | 9dpa | 167.4506451 | 158.4904611 | 162.9705531 | -0.074273675 |
| homeostatic | 9dpa | 266.7962498 | 234.9270021 | 250.861626 | -0.186170987 |
| homeostatic | 9dpa | 61.54406985 | 67.49032268 | 64.51719626 | 0.128378585 |
| homeostatic | 9dpa | 157.9709074 | 145.7970712 | 151.8839893 | -0.122667331 |
| homeostatic | 9dpa | 22.94247043 | 31.39682169 | 27.16964606 | 0.445453598 |
| homeostatic | 9dpa | 110.6467351 | 123.2111811 | 116.9289581 | 0.155092744 |
| homeostatic | 9dpa | 43.0938085 | 10.91378773 | 27.00379812 | -1.982093257 |
| homeostatic | 9dpa | 766.2443427 | 818.1875314 | 792.215937 | 0.096306229 |
| homeostatic | 9dpa | 30.20157029 | 72.1385039 | 51.17003709 | 1.256618046 |
| homeostatic | 9dpa | 22221.15416 | 20293.46369 | 21257.30893 | -0.130891378 |
| homeostatic | 9dpa | 24.68896567 | 41.55753102 | 33.12324835 | 0.753271337 |
| homeostatic | 9dpa | 27.53373444 | 23.63413087 | 25.58393265 | -0.203518046 |
| homeostatic | 9dpa | 38.13831168 | 46.51969789 | 42.32900479 | 0.284912095 |
| homeostatic | 9dpa | 73.44841815 | 288.8672733 | 181.1578457 | 1.975667307 |
| homeostatic | 9dpa | 72.60102359 | 79.49263088 | 76.04682724 | 0.133720826 |
| homeostatic | 9dpa | 27.817373 | 14.35369728 | 21.08553514 | -0.952751127 |
| homeostatic | 9dpa | 129.1013904 | 115.6771346 | 122.3892625 | -0.161165526 |
| homeostatic | 9dpa | 21.88777119 | 11.226241 | 16.55700609 | -0.967045582 |
| homeostatic | 9dpa | 82.75429681 | 26.74089201 | 54.74759441 | -1.630655786 |
| homeostatic | 9dpa | 34.04179362 | 8.629506581 | 21.3356501 | -1.981098274 |
| homeostatic | 9dpa | 130.9537655 | 164.0922086 | 147.5229871 | 0.323579665 |
| homeostatic | 9dpa | 108.028339 | 69.26958365 | 88.6489613 | -0.641911637 |
| homeostatic | 9dpa | 56.95125478 | 65.83461028 | 61.39293253 | 0.2102074 |
| homeostatic | 9dpa | 92.62946055 | 155.5816744 | 124.1055675 | 0.748356187 |
| homeostatic | 9dpa | 730.0050183 | 770.0212643 | 750.0131413 | 0.075421147 |

| | | | | | |
|---|---|---|---|---|---|
| homeostatic | 9dpa | 51.38382736 | 46.20510229 | 48.79446482 | -0.162861024 |
| homeostatic | 9dpa | 579.6408059 | 608.4994228 | 594.0701144 | 0.068867786 |
| homeostatic | 9dpa | 727.8352258 | 853.1311937 | 790.4832098 | 0.228434061 |
| homeostatic | 9dpa | 316.5408318 | 195.5805907 | 256.0607113 | -0.694006422 |
| homeostatic | 9dpa | 207.7171563 | 180.913643 | 194.3153996 | -0.200068562 |
| homeostatic | 9dpa | 98.0887652 | 73.65404743 | 85.87140631 | -0.411419321 |
| homeostatic | 9dpa | 28.07358018 | 33.00208728 | 30.53783373 | 0.229479244 |
| homeostatic | 9dpa | 58.04817402 | 19.08932761 | 38.56875082 | -1.602781242 |
| homeostatic | 9dpa | 22.19528455 | 36.12942388 | 29.16235422 | 0.703161514 |
| homeostatic | 9dpa | 260.6146296 | 295.2488439 | 277.9317367 | 0.18092063 |
| homeostatic | 9dpa | 150.7832069 | 74.78785031 | 112.7855286 | -1.012308905 |
| homeostatic | 9dpa | 8.902838564 | 35.06632005 | 21.98457931 | 1.977979991 |
| homeostatic | 9dpa | 91.36696333 | 102.5334251 | 96.95019424 | 0.169032354 |
| homeostatic | 9dpa | 267.7360781 | 233.8412764 | 250.7886773 | -0.194844039 |
| homeostatic | 9dpa | 42.81093303 | 46.63148136 | 44.7212072 | 0.124729638 |
| homeostatic | 9dpa | 50.95352109 | 61.48389236 | 56.21870673 | 0.277985025 |
| homeostatic | 9dpa | 37.01411378 | 19.06751103 | 28.0408124 | -0.957743993 |
| homeostatic | 9dpa | 27.01405334 | 22.34259092 | 24.67832213 | -0.294314985 |
| homeostatic | 9dpa | 17.21206391 | 53.28875484 | 35.25040938 | 1.629412009 |
| homeostatic | 9dpa | 94.46612769 | 106.1239816 | 100.2950547 | 0.161367874 |
| homeostatic | 9dpa | 250.3922723 | 206.959978 | 228.6761251 | -0.27465664 |
| homeostatic | 9dpa | 934.2360017 | 878.0392905 | 906.1376461 | -0.091206544 |
| homeostatic | 9dpa | 12.85345297 | 50.53812106 | 31.69578701 | 1.974291589 |
| homeostatic | 9dpa | 203.6506644 | 233.2783397 | 218.4645021 | 0.196460318 |
| homeostatic | 9dpa | 52.13561589 | 61.87205738 | 57.00383663 | 0.249013242 |
| homeostatic | 9dpa | 123.9287835 | 104.81181 | 114.3702968 | -0.239214597 |
| homeostatic | 9dpa | 54.22753023 | 113.1137794 | 83.6706548 | 1.060351986 |
| homeostatic | 9dpa | 22.429969 | 43.1777279 | 32.80384845 | 0.946109783 |
| homeostatic | 9dpa | 55.71700817 | 28.17566216 | 41.94633517 | -0.98608732 |
| homeostatic | 9dpa | 73.2188282 | 62.87451527 | 68.04667174 | -0.226593377 |
| homeostatic | 9dpa | 45.72014986 | 59.4303201 | 52.57523498 | 0.374038649 |
| homeostatic | 9dpa | 79.07374287 | 62.15537931 | 70.61456109 | -0.348010391 |
| homeostatic | 9dpa | 86.28632017 | 73.7728407 | 80.02958043 | -0.222099174 |
| homeostatic | 9dpa | 931.3890296 | 875.8361307 | 903.6125802 | -0.08706162 |
| homeostatic | 9dpa | 178.1784269 | 159.1865802 | 168.6825036 | -0.161338217 |
| homeostatic | 9dpa | 46.1785719 | 53.88513875 | 50.03185533 | 0.21398165 |
| homeostatic | 9dpa | 1507.991365 | 1402.852904 | 1455.422135 | -0.103185167 |
| homeostatic | 9dpa | 9.873587355 | 38.77161638 | 24.32260187 | 1.973730328 |
| homeostatic | 9dpa | 13.58938202 | 40.60726125 | 27.09832163 | 1.581080671 |
| homeostatic | 9dpa | 17.19472827 | 51.08285519 | 34.13879173 | 1.5721925 |
| homeostatic | 9dpa | 115.264781 | 135.9092845 | 125.5870328 | 0.239166324 |
| homeostatic | 9dpa | 273.2378645 | 259.4192811 | 266.3285728 | -0.082679845 |
| homeostatic | 9dpa | 690.9690664 | 613.8465819 | 652.4078242 | -0.170209768 |
| homeostatic | 9dpa | 42.6418898 | 47.46352936 | 45.05270958 | 0.153673095 |
| homeostatic | 9dpa | 263.7645922 | 289.2081562 | 276.4863742 | 0.132233217 |

| | | | | | |
|---|---|---|---|---|---|
| homeostatic | 9dpa | 29.48609759 | 45.97278596 | 37.72944178 | 0.637256537 |
| homeostatic | 9dpa | 123.2696647 | 151.2889585 | 137.2793116 | 0.292926172 |
| homeostatic | 9dpa | 248.507881 | 271.821957 | 260.164919 | 0.133428709 |
| homeostatic | 9dpa | 457.6011983 | 513.0295994 | 485.3153989 | 0.16693411 |
| homeostatic | 9dpa | 31.95201093 | 28.22936493 | 30.09068793 | -0.180080572 |
| homeostatic | 9dpa | 33.23506341 | 80.73461879 | 56.9848411 | 1.280306401 |
| homeostatic | 9dpa | 45.23042407 | 35.60778767 | 40.41910587 | -0.33457657 |
| homeostatic | 9dpa | 944.3870421 | 996.8202702 | 970.6036561 | 0.077569787 |
| homeostatic | 9dpa | 33.14805344 | 78.54718808 | 55.84762076 | 1.245346934 |
| homeostatic | 9dpa | 16.79851882 | 33.33189295 | 25.06520589 | 0.986195562 |
| homeostatic | 9dpa | 48.28353493 | 59.75832474 | 54.02092983 | 0.308253435 |
| homeostatic | 9dpa | 247.1258388 | 207.7475192 | 227.436679 | -0.251577475 |
| homeostatic | 9dpa | 449.483247 | 427.4713467 | 438.4772969 | -0.071006451 |
| homeostatic | 9dpa | 27.462523 | 8.889538909 | 18.17603095 | -1.623829959 |
| homeostatic | 9dpa | 18.79313128 | 28.36331565 | 23.57822347 | 0.59511323 |
| homeostatic | 9dpa | 32.74937829 | 13.55101322 | 23.15019575 | -1.27253119 |
| homeostatic | 9dpa | 6.101355193 | 23.96521642 | 15.03328581 | 1.975192588 |
| homeostatic | 9dpa | 209.2377302 | 237.3205504 | 223.2791403 | 0.180624371 |
| homeostatic | 9dpa | 251.0526113 | 149.4573182 | 200.2549648 | -0.748742583 |
| homeostatic | 9dpa | 101.3933114 | 81.7946341 | 91.59397278 | -0.307949804 |
| homeostatic | 9dpa | 1592.428371 | 1514.028691 | 1553.228531 | -0.071616179 |
| homeostatic | 9dpa | 8.574431124 | 33.639529 | 21.10698006 | 1.971703332 |
| homeostatic | 9dpa | 2678.427723 | 2456.466797 | 2567.44726 | -0.124865399 |
| homeostatic | 9dpa | 43.7565268 | 37.81821734 | 40.78737207 | -0.211377831 |
| homeostatic | 9dpa | 62.57549421 | 77.25761889 | 69.91655655 | 0.304448367 |
| homeostatic | 9dpa | 13.37857794 | 25.20735876 | 19.29296835 | 0.912807825 |
| homeostatic | 9dpa | 8.834262371 | 34.65202393 | 21.74314315 | 1.97094095 |
| homeostatic | 9dpa | 47.71790846 | 35.78964113 | 41.7537748 | -0.421570921 |
| homeostatic | 9dpa | 1243.172004 | 1348.585567 | 1295.878785 | 0.118500847 |
| homeostatic | 9dpa | 569.21811 | 621.5652977 | 595.3917038 | 0.12623776 |
| homeostatic | 9dpa | 38.06508387 | 74.36754663 | 56.21631525 | 0.966621629 |
| homeostatic | 9dpa | 48.54647358 | 38.74037366 | 43.64342362 | -0.321151968 |
| homeostatic | 9dpa | 57.92338397 | 42.74487533 | 50.33412965 | -0.436459586 |
| homeostatic | 9dpa | 273.9654003 | 255.3222561 | 264.6438282 | -0.106142905 |
| homeostatic | 9dpa | 80.26365551 | 106.4379133 | 93.35078443 | 0.410352264 |
| homeostatic | 9dpa | 17.51321345 | 26.96453027 | 22.23887186 | 0.62066867 |
| homeostatic | 9dpa | 94.99503441 | 77.26912654 | 86.13208048 | -0.289846004 |
| homeostatic | 9dpa | 95.27033186 | 129.6959686 | 112.4831502 | 0.441291025 |
| homeostatic | 9dpa | 265.781651 | 212.4250103 | 239.1033306 | -0.324269114 |
| homeostatic | 9dpa | 82.97623978 | 34.37196145 | 58.67410062 | -1.271652877 |
| homeostatic | 9dpa | 90.03729778 | 46.42411748 | 68.23070763 | -0.954028161 |
| homeostatic | 9dpa | 182.3489578 | 167.05352 | 174.7012389 | -0.12616897 |
| homeostatic | 9dpa | 48.32830114 | 60.76265084 | 54.54547599 | 0.330167444 |
| homeostatic | 9dpa | 57.33963672 | 51.3412376 | 54.34043716 | -0.156894375 |
| homeostatic | 9dpa | 76.13241565 | 96.60646748 | 86.36944157 | 0.348267422 |

| | | | | | |
|---|---|---|---|---|---|
| homeostatic | 9dpa | 20.86459675 | 28.09513495 | 24.47986585 | 0.428508878 |
| homeostatic | 9dpa | 137.8442138 | 119.8482386 | 128.8462262 | -0.196058992 |
| homeostatic | 9dpa | 42.50931075 | 34.46642134 | 38.48786604 | -0.301406732 |
| homeostatic | 9dpa | 51.64876848 | 27.44029206 | 39.54453027 | -0.912181741 |
| homeostatic | 9dpa | 67.95506917 | 60.45334763 | 64.2042084 | -0.175356321 |
| homeostatic | 9dpa | 71.33990815 | 144.1445389 | 107.7422235 | 1.014477165 |
| homeostatic | 9dpa | 75.77541051 | 42.86795321 | 59.32168186 | -0.819564557 |
| homeostatic | 9dpa | 28.27450163 | 34.7137578 | 31.49412971 | 0.29407568 |
| homeostatic | 9dpa | 150.2574785 | 172.1744097 | 161.2159441 | 0.194245614 |
| homeostatic | 9dpa | 18.55300442 | 4.724828978 | 11.6389167 | -1.973017547 |
| homeostatic | 9dpa | 18.55300442 | 4.724828978 | 11.6389167 | -1.973017547 |
| homeostatic | 9dpa | 43.60865823 | 30.8495052 | 37.22908171 | -0.499754333 |
| homeostatic | 9dpa | 83.69578076 | 95.65058278 | 89.67318177 | 0.185357742 |
| homeostatic | 9dpa | 44.9986953 | 60.17753192 | 52.58811361 | 0.414744591 |
| homeostatic | 9dpa | 11.17274359 | 43.62097547 | 27.39685953 | 1.965724856 |
| homeostatic | 9dpa | 373.9604488 | 719.6216546 | 546.7910517 | 0.94444653 |
| homeostatic | 9dpa | 57.55049437 | 44.31655979 | 50.93352708 | -0.369126332 |
| homeostatic | 9dpa | 52.55085144 | 66.5267643 | 59.53880787 | 0.340061499 |
| homeostatic | 9dpa | 89.37301989 | 114.8868691 | 102.1299445 | 0.360462569 |
| homeostatic | 9dpa | 90.57046592 | 112.0171666 | 101.2938163 | 0.309442778 |
| homeostatic | 9dpa | 64.922235 | 56.17123252 | 60.54673376 | -0.216872177 |
| homeostatic | 9dpa | 104.1034783 | 90.60385646 | 97.35366736 | -0.198299183 |
| homeostatic | 9dpa | 129.4119325 | 114.4084763 | 121.9102044 | -0.176966824 |
| homeostatic | 9dpa | 339.8670238 | 317.866616 | 328.8668199 | -0.094897951 |
| homeostatic | 9dpa | 88.31756803 | 96.4172578 | 92.36741292 | 0.11789378 |
| homeostatic | 9dpa | 355.8490323 | 315.5571956 | 335.7031139 | -0.171181317 |
| homeostatic | 9dpa | 77.88254769 | 103.5634874 | 90.72301755 | 0.409092588 |
| homeostatic | 9dpa | 618.4908457 | 582.4618617 | 600.4763537 | -0.086667674 |
| homeostatic | 9dpa | 164.0036882 | 81.08574492 | 122.5447166 | -1.016881465 |
| homeostatic | 9dpa | 237.1166644 | 204.3525627 | 220.7346136 | -0.212244447 |
| homeostatic | 9dpa | 49.81056407 | 38.38911397 | 44.09983902 | -0.382602696 |
| homeostatic | 9dpa | 105.3749675 | 126.3640998 | 115.8695337 | 0.262307867 |
| homeostatic | 9dpa | 101.3764816 | 115.3580126 | 108.3672471 | 0.190106108 |
| homeostatic | 9dpa | 294.1455389 | 319.0837865 | 306.6146627 | 0.118750684 |
| homeostatic | 9dpa | 255.2598204 | 224.971063 | 240.1154417 | -0.185614703 |
| homeostatic | 9dpa | 71.98334437 | 59.11969921 | 65.55152179 | -0.278447615 |
| homeostatic | 9dpa | 15.23317759 | 35.39581069 | 25.31449414 | 1.217695833 |
| homeostatic | 9dpa | 122.5521028 | 111.3554798 | 116.9537913 | -0.143484555 |
| homeostatic | 9dpa | 32.10974636 | 25.72670143 | 28.91822389 | -0.339755391 |
| homeostatic | 9dpa | 162.8482607 | 117.3555822 | 140.1019214 | -0.471793737 |
| homeostatic | 9dpa | 88.97303665 | 36.78661199 | 62.87982432 | -1.276185861 |
| homeostatic | 9dpa | 1520.57444 | 1597.492913 | 1559.033677 | 0.070979649 |
| homeostatic | 9dpa | 11.12854821 | 43.32022786 | 27.22438803 | 1.961806351 |
| homeostatic | 9dpa | 3449.717957 | 3587.234697 | 3518.476327 | 0.056892785 |
| homeostatic | 9dpa | 48.42628613 | 53.36954251 | 50.89791432 | 0.134781181 |

| | | | | | |
|---|---|---|---|---|---|
| homeostatic | 9dpa | 37.55885019 | 113.2059736 | 75.38241192 | 1.59201116 |
| homeostatic | 9dpa | 145.076795 | 178.9691047 | 162.0229499 | 0.305103188 |
| homeostatic | 9dpa | 471.6543935 | 546.5867039 | 509.1205487 | 0.212030529 |
| homeostatic | 9dpa | 75.29810152 | 81.94454249 | 78.621322 | 0.116392788 |
| homeostatic | 9dpa | 28.49844733 | 23.86178261 | 26.18011497 | -0.263111677 |
| homeostatic | 9dpa | 110.7919491 | 118.7909729 | 114.791461 | 0.092929889 |
| homeostatic | 9dpa | 59.88231246 | 54.41519676 | 57.14875461 | -0.150413941 |
| homeostatic | 9dpa | 67.03397613 | 105.2935552 | 86.16376569 | 0.651868411 |
| homeostatic | 9dpa | 77.22428315 | 60.06851681 | 68.64639998 | -0.354710658 |
| homeostatic | 9dpa | 18.84651749 | 24.75058246 | 21.79854997 | 0.393729461 |
| homeostatic | 9dpa | 30.02159372 | 15.45990683 | 22.74075027 | -0.956287026 |
| homeostatic | 9dpa | 48.14326013 | 39.59573302 | 43.86949657 | -0.281766841 |
| homeostatic | 9dpa | 61.00600371 | 25.82409739 | 43.41505055 | -1.241011286 |
| homeostatic | 9dpa | 48.66499458 | 44.80844918 | 46.73672188 | -0.134229679 |
| homeostatic | 9dpa | 57.06885002 | 48.30132762 | 52.68508882 | -0.236983821 |
| homeostatic | 9dpa | 175.3265255 | 194.7648548 | 185.0456901 | 0.15332306 |
| homeostatic | 9dpa | 8.59464917 | 26.34707234 | 17.47086076 | 1.617978458 |
| homeostatic | 9dpa | 119.2553666 | 60.44691144 | 89.85113903 | -0.979755224 |
| homeostatic | 9dpa | 21.38160444 | 5.500767745 | 13.44118609 | -1.965189938 |
| homeostatic | 9dpa | 47.27359248 | 15.73615906 | 31.50487577 | -1.58782217 |
| homeostatic | 9dpa | 30.91861528 | 20.20947738 | 25.56404633 | -0.611367173 |
| homeostatic | 9dpa | 57.69145992 | 67.68373808 | 62.687599 | 0.230935954 |
| homeostatic | 9dpa | 14.52269075 | 28.86087427 | 21.69178251 | 0.991239777 |
| homeostatic | 9dpa | 336.1850552 | 320.6681703 | 328.4266128 | -0.07391314 |
| homeostatic | 9dpa | 191.9761844 | 98.20768574 | 145.0919351 | -0.966365351 |
| homeostatic | 9dpa | 33.31794015 | 14.01302065 | 23.6654804 | -1.248753685 |
| homeostatic | 9dpa | 75.84284051 | 100.8895523 | 88.36619641 | 0.412143224 |
| homeostatic | 9dpa | 39.36249671 | 16.84536619 | 28.10393145 | -1.226116725 |
| homeostatic | 9dpa | 86.01546847 | 77.71012513 | 81.8627968 | -0.152965047 |
| homeostatic | 9dpa | 55.14612509 | 44.38973441 | 49.76792975 | -0.305521927 |
| homeostatic | 9dpa | 557.6712102 | 526.1217419 | 541.8964761 | -0.081368985 |
| homeostatic | 9dpa | 92.37558843 | 57.77619174 | 75.07589009 | -0.676342748 |
| homeostatic | 9dpa | 29.08939356 | 112.8192072 | 70.95430039 | 1.954513618 |
| homeostatic | 9dpa | 72.77482863 | 23.7668716 | 48.27085011 | -1.61499612 |
| homeostatic | 9dpa | 1653.992534 | 1589.051993 | 1621.522263 | -0.057334841 |
| homeostatic | 9dpa | 664.1777385 | 618.8261912 | 641.5019648 | -0.103074649 |
| homeostatic | 9dpa | 46.69065904 | 19.82069252 | 33.25567578 | -1.236917651 |
| homeostatic | 9dpa | 121.5849483 | 148.4119222 | 134.9984352 | 0.290549906 |
| homeostatic | 9dpa | 138.0810037 | 129.4956868 | 133.7883452 | -0.102992525 |
| homeostatic | 9dpa | 1648.784655 | 1502.619467 | 1575.702061 | -0.133232675 |
| homeostatic | 9dpa | 95.72454742 | 108.8860853 | 102.3053164 | 0.188586048 |
| homeostatic | 9dpa | 54.66456716 | 40.70118986 | 47.68287851 | -0.430361852 |
| homeostatic | 9dpa | 67.76245568 | 22.44293764 | 45.10269666 | -1.594312044 |
| homeostatic | 9dpa | 43.14708439 | 17.96309427 | 30.55508933 | -1.267766055 |
| homeostatic | 9dpa | 345.3204829 | 362.4298449 | 353.8751639 | 0.066244605 |

| | | | | | |
|---|---|---|---|---|---|
| homeostatic | 9dpa | 47.06200187 | 56.45460504 | 51.75830346 | 0.254872956 |
| homeostatic | 9dpa | 1560.586477 | 1754.036431 | 1657.311454 | 0.168146908 |
| homeostatic | 9dpa | 96.69292707 | 110.7525339 | 103.7227305 | 0.204203669 |
| homeostatic | 9dpa | 175.2444271 | 157.9513613 | 166.5978942 | -0.151119962 |
| homeostatic | 9dpa | 35.33314055 | 136.5811466 | 85.95714359 | 1.951126236 |
| homeostatic | 9dpa | 14.01147404 | 22.18763709 | 18.09955557 | 0.664610347 |
| homeostatic | 9dpa | 79.19288397 | 49.23067242 | 64.2117782 | -0.688307545 |
| homeostatic | 9dpa | 495.7766696 | 474.3104926 | 485.0435811 | -0.063883921 |
| homeostatic | 9dpa | 28.17332675 | 34.96153731 | 31.56743203 | 0.303886837 |
| homeostatic | 9dpa | 27.78295257 | 53.05296372 | 40.41795814 | 0.932321417 |
| homeostatic | 9dpa | 23.58124006 | 37.94346592 | 30.76235299 | 0.681938198 |
| homeostatic | 9dpa | 33.78902543 | 44.61208106 | 39.20055324 | 0.40132323 |
| homeostatic | 9dpa | 39.79372915 | 45.07381973 | 42.43377444 | 0.172983141 |
| homeostatic | 9dpa | 30.18818262 | 15.47725004 | 22.83271633 | -0.959275308 |
| homeostatic | 9dpa | 26.21538377 | 18.88817476 | 22.55177927 | -0.472684064 |
| homeostatic | 9dpa | 25.59267344 | 6.599034444 | 16.09585394 | -1.956693689 |
| homeostatic | 9dpa | 178.0517687 | 161.2464722 | 169.6491204 | -0.148060367 |
| homeostatic | 9dpa | 337.5525128 | 308.0826897 | 322.8176012 | -0.133123806 |
| homeostatic | 9dpa | 323.0365164 | 283.1145559 | 303.0755362 | -0.191314088 |
| homeostatic | 9dpa | 122.4979999 | 97.76247509 | 110.1302375 | -0.321238351 |
| homeostatic | 9dpa | 66.64607217 | 55.37671235 | 61.01139226 | -0.259200419 |
| homeostatic | 9dpa | 74.21076491 | 45.77690084 | 59.99383288 | -0.695871284 |
| homeostatic | 9dpa | 135.2732787 | 116.2992291 | 125.7862539 | -0.214913554 |
| homeostatic | 9dpa | 317.2473348 | 267.8333901 | 292.5403625 | -0.247422232 |
| homeostatic | 9dpa | 40.85340241 | 17.38517525 | 29.11928883 | -1.229457759 |
| homeostatic | 9dpa | 317.2457402 | 292.5214964 | 304.8836183 | -0.119717407 |
| homeostatic | 9dpa | 536.8813151 | 440.8261315 | 488.8537233 | -0.285408952 |
| homeostatic | 9dpa | 125.7585837 | 32.60131995 | 79.1799518 | -1.947556922 |
| homeostatic | 9dpa | 98.6995249 | 83.9158982 | 91.30771155 | -0.233111355 |
| homeostatic | 9dpa | 24.71705567 | 8.121888547 | 16.41947211 | -1.606921114 |
| homeostatic | 9dpa | 218.1783818 | 189.7503246 | 203.9643532 | -0.205654638 |
| homeostatic | 9dpa | 218.1783818 | 189.7503246 | 203.9643532 | -0.205654638 |
| homeostatic | 9dpa | 298.1256133 | 320.0654647 | 309.095539 | 0.106731322 |
| homeostatic | 9dpa | 62.99953996 | 21.06614842 | 42.03284419 | -1.581054475 |
| homeostatic | 9dpa | 95.12551458 | 81.05836632 | 88.09194045 | -0.227793434 |
| homeostatic | 9dpa | 582.9055935 | 559.9130208 | 571.4093071 | -0.058424074 |
| homeostatic | 9dpa | 7555.419459 | 8273.856443 | 7914.637951 | 0.13104461 |
| homeostatic | 9dpa | 4282.352646 | 4040.777277 | 4161.564961 | -0.084248216 |
| homeostatic | 9dpa | 126.1139244 | 134.411021 | 130.2624727 | 0.09170663 |
| homeostatic | 9dpa | 204.7427491 | 237.4105113 | 221.0766302 | 0.215843902 |
| homeostatic | 9dpa | 147.2887992 | 125.7116652 | 136.5002322 | -0.232508548 |
| homeostatic | 9dpa | 67.03997546 | 94.82235754 | 80.9311665 | 0.499481622 |
| homeostatic | 9dpa | 1284.630227 | 1375.687488 | 1330.158858 | 0.097705907 |
| homeostatic | 9dpa | 155.5487505 | 90.40279767 | 122.9757741 | -0.783857717 |
| homeostatic | 9dpa | 9.921963694 | 29.87919491 | 19.9005793 | 1.587577429 |

| | | | | | |
|---|---|---|---|---|---|
| homeostatic | 9dpa | 330.2365577 | 290.3422837 | 310.2894207 | -0.188161889 |
| homeostatic | 9dpa | 60.36007165 | 54.66751895 | 57.5137953 | -0.143731045 |
| homeostatic | 9dpa | 56.02870388 | 50.46624984 | 53.24747686 | -0.163780732 |
| homeostatic | 9dpa | 31.2654717 | 40.42818911 | 35.8468304 | 0.370025753 |
| homeostatic | 9dpa | 59.28660757 | 72.28221345 | 65.78441051 | 0.289958517 |
| homeostatic | 9dpa | 24.82230482 | 13.3875813 | 19.10494306 | -0.885692638 |
| homeostatic | 9dpa | 570.8941284 | 651.2738655 | 611.083997 | 0.191444616 |
| homeostatic | 9dpa | 37.0866548 | 12.35552777 | 24.72109129 | -1.580333044 |
| homeostatic | 9dpa | 163.8653971 | 147.8482786 | 155.8568379 | -0.144465718 |
| homeostatic | 9dpa | 278.7169801 | 1070.736947 | 674.7269637 | 1.941554855 |
| homeostatic | 9dpa | 138.9465649 | 149.7436323 | 144.3450986 | 0.098018037 |
| homeostatic | 9dpa | 232.6125252 | 255.2417037 | 243.9271145 | 0.130002414 |
| homeostatic | 9dpa | 41.16804086 | 64.61531008 | 52.89167547 | 0.649775979 |
| homeostatic | 9dpa | 70.34755588 | 34.48425515 | 52.41590551 | -1.030649413 |
| homeostatic | 9dpa | 8.320029809 | 24.85805919 | 16.5890445 | 1.581718908 |
| homeostatic | 9dpa | 724.7282509 | 660.2022985 | 692.4652747 | -0.135937197 |
| homeostatic | 9dpa | 44.77725398 | 57.06479287 | 50.92102342 | 0.348117439 |
| homeostatic | 9dpa | 213.865829 | 241.6234196 | 227.7446243 | 0.174215889 |
| homeostatic | 9dpa | 49.78036343 | 56.91860926 | 53.34948635 | 0.182687258 |
| homeostatic | 9dpa | 32.75434224 | 36.88702614 | 34.82068419 | 0.155667069 |
| homeostatic | 9dpa | 28.69343026 | 22.36274428 | 25.52808727 | -0.347402089 |
| homeostatic | 9dpa | 65.33949748 | 111.6906392 | 88.51506835 | 0.771918359 |
| homeostatic | 9dpa | 357.1446193 | 381.0536399 | 369.0991296 | 0.089720108 |
| homeostatic | 9dpa | 2682.944471 | 2842.691125 | 2762.817798 | 0.08369385 |
| homeostatic | 9dpa | 127.8858597 | 144.5773113 | 136.2315855 | 0.173482704 |
| homeostatic | 9dpa | 110.1818656 | 94.37759729 | 102.2797315 | -0.221225382 |
| homeostatic | 9dpa | 210.1898348 | 196.661784 | 203.4258094 | -0.091394361 |
| homeostatic | 9dpa | 100.0061515 | 89.91067743 | 94.95841447 | -0.1514886 |
| homeostatic | 9dpa | 1411.369167 | 1365.358385 | 1388.363776 | -0.047911334 |
| homeostatic | 9dpa | 42.11400782 | 47.68807941 | 44.90104362 | 0.177591272 |
| homeostatic | 9dpa | 119.0089617 | 108.9207006 | 113.9648312 | -0.137452828 |
| homeostatic | 9dpa | 136.6604531 | 156.6522825 | 146.6563678 | 0.193921565 |
| homeostatic | 9dpa | 33.56105378 | 40.04071508 | 36.80088443 | 0.267238575 |
| homeostatic | 9dpa | 66.98027953 | 34.2231445 | 50.60171201 | -0.969470694 |
| homeostatic | 9dpa | 39.46619432 | 48.09349486 | 43.77984459 | 0.279911422 |
| homeostatic | 9dpa | 387.2962277 | 427.6871351 | 407.4916814 | 0.142322507 |
| homeostatic | 9dpa | 38.04422459 | 9.898551667 | 23.97138813 | -1.94291423 |
| homeostatic | 9dpa | 32.78318358 | 10.86710665 | 21.82514511 | -1.592394223 |
| homeostatic | 9dpa | 290.7331161 | 273.5324271 | 282.1327716 | -0.08513389 |
| homeostatic | 9dpa | 17.37026573 | 32.83119392 | 25.10072982 | 0.916707759 |
| homeostatic | 9dpa | 104.2762197 | 117.882089 | 111.0791544 | 0.171552424 |
| homeostatic | 9dpa | 141.2725647 | 85.91203276 | 113.5922987 | -0.717973801 |
| homeostatic | 9dpa | 1649.335334 | 1749.804926 | 1699.57013 | 0.084419896 |
| homeostatic | 9dpa | 455.0208767 | 501.6444768 | 478.3326767 | 0.143320847 |
| homeostatic | 9dpa | 16.91739394 | 49.87880018 | 33.39809706 | 1.560987384 |

| | | | | | |
|---|---|---|---|---|---|
| homeostatic | 9dpa | 25.91423448 | 50.57807953 | 38.24615701 | 0.967150674 |
| homeostatic | 9dpa | 23.66414338 | 7.614270513 | 15.63920695 | -1.637124711 |
| homeostatic | 9dpa | 62.51245674 | 53.61067378 | 58.06156526 | -0.207695228 |
| homeostatic | 9dpa | 33.45978153 | 14.55988211 | 24.00983182 | -1.196376473 |
| homeostatic | 9dpa | 28.03920849 | 36.09358218 | 32.06639533 | 0.35945027 |
| homeostatic | 9dpa | 70.26510609 | 64.80331442 | 67.53421026 | -0.11165372 |
| homeostatic | 9dpa | 825.5834551 | 850.1444698 | 837.8639624 | 0.040562041 |
| homeostatic | 9dpa | 30.15924327 | 12.8560923 | 21.50766779 | -1.233608721 |
| homeostatic | 9dpa | 115.9877766 | 179.9576735 | 147.972725 | 0.634047911 |
| homeostatic | 9dpa | 32.73873702 | 97.3419 | 65.04031851 | 1.572196092 |
| homeostatic | 9dpa | 488.4080907 | 513.4948076 | 500.9514492 | 0.071571179 |
| homeostatic | 9dpa | 24.54143679 | 31.82387281 | 28.1826548 | 0.364847976 |
| homeostatic | 9dpa | 20.10924914 | 39.4775879 | 29.79341852 | 0.972025122 |
| homeostatic | 9dpa | 127.9845739 | 119.8453911 | 123.9149825 | -0.099642524 |
| homeostatic | 9dpa | 56.28857233 | 51.43286629 | 53.86071931 | -0.122267074 |
| homeostatic | 9dpa | 3176.297484 | 3040.073628 | 3108.185556 | -0.062607697 |
| homeostatic | 9dpa | 65.95004794 | 28.38615766 | 47.1681028 | -1.213622193 |
| homeostatic | 9dpa | 264.5685842 | 245.6403059 | 255.104445 | -0.111132421 |
| homeostatic | 9dpa | 106.4279956 | 93.11659436 | 99.77229496 | -0.190905291 |
| homeostatic | 9dpa | 112.1597172 | 56.45742161 | 84.30856938 | -0.990742114 |
| homeostatic | 9dpa | 29.18693707 | 7.614270513 | 18.40060379 | -1.939184692 |
| homeostatic | 9dpa | 63.03841394 | 16.49758611 | 39.76800003 | -1.934603851 |
| homeostatic | 9dpa | 61.04919802 | 31.95861003 | 46.50390403 | -0.935981565 |
| homeostatic | 9dpa | 135.4260882 | 112.1562421 | 123.7911652 | -0.269420372 |
| homeostatic | 9dpa | 73.45701863 | 82.88047765 | 78.16874814 | 0.17228545 |
| homeostatic | 9dpa | 69.60551439 | 63.04203211 | 66.32377325 | -0.150203828 |
| homeostatic | 9dpa | 25.37842909 | 20.86960872 | 23.12401891 | -0.281948003 |
| homeostatic | 9dpa | 85.16075379 | 36.13856131 | 60.64965755 | -1.237116342 |
| homeostatic | 9dpa | 54.55974631 | 66.01232957 | 60.28603794 | 0.272699063 |
| homeostatic | 9dpa | 76.89966816 | 49.59946462 | 63.24956639 | -0.629969723 |
| homeostatic | 9dpa | 423.2440077 | 454.9434585 | 439.0937331 | 0.102997506 |
| homeostatic | 9dpa | 2359.988426 | 2460.740334 | 2410.36438 | 0.060737922 |
| homeostatic | 9dpa | 249.1555637 | 232.3229617 | 240.7392627 | -0.101174866 |
| homeostatic | 9dpa | 131.3254567 | 141.2733991 | 136.2994279 | 0.103705342 |
| homeostatic | 9dpa | 28.66484567 | 19.40595083 | 24.03539825 | -0.568259468 |
| homeostatic | 9dpa | 61.49992079 | 26.11321524 | 43.80656802 | -1.235884475 |
| homeostatic | 9dpa | 22.95985182 | 29.65774695 | 26.30879938 | 0.375099828 |
| homeostatic | 9dpa | 369.874017 | 321.4962788 | 345.6851479 | -0.200397248 |
| homeostatic | 9dpa | 160.7145514 | 150.5450899 | 155.6298207 | -0.098660694 |
| homeostatic | 9dpa | 76.16826398 | 66.23163691 | 71.19995044 | -0.211161954 |
| homeostatic | 9dpa | 47.77976889 | 12.52952653 | 30.15464771 | -1.933829916 |
| homeostatic | 9dpa | 16.74245486 | 28.064478 | 22.40346643 | 0.742611612 |
| homeostatic | 9dpa | 92.34250193 | 57.98717412 | 75.16483802 | -0.673061869 |
| homeostatic | 9dpa | 44.91818426 | 39.97463216 | 42.44640821 | -0.168069244 |
| homeostatic | 9dpa | 164.1373257 | 197.6714547 | 180.9043902 | 0.268582153 |

| | | | | | |
|---|---|---|---|---|---|
| homeostatic | 9dpa | 575.6011768 | 546.4052759 | 561.0032263 | -0.073927407 |
| homeostatic | 9dpa | 32.16665008 | 28.80221914 | 30.48443461 | -0.179422838 |
| homeostatic | 9dpa | 5261.200765 | 5529.416765 | 5395.308765 | 0.071679842 |
| homeostatic | 9dpa | 81.45572136 | 71.07061079 | 76.26316608 | -0.200462504 |
| homeostatic | 9dpa | 49.01171813 | 30.5184114 | 39.76506476 | -0.680672524 |
| homeostatic | 9dpa | 90.28326892 | 106.379869 | 98.33156897 | 0.231535009 |
| homeostatic | 9dpa | 337.1096551 | 366.4018966 | 351.7557759 | 0.118602655 |
| homeostatic | 9dpa | 90.51171772 | 30.23890546 | 60.37531159 | -1.581784981 |
| homeostatic | 9dpa | 26.99693023 | 11.54294327 | 19.26993675 | -1.22156096 |
| homeostatic | 9dpa | 29.12960764 | 23.97014726 | 26.54987745 | -0.280185581 |
| homeostatic | 9dpa | 513.6779556 | 442.554027 | 478.1159913 | -0.217055291 |
| homeostatic | 9dpa | 302.5157039 | 372.9437287 | 337.7297163 | 0.301636843 |
| homeostatic | 9dpa | 192.7110402 | 171.6424744 | 182.1767573 | -0.165590223 |
| homeostatic | 9dpa | 118.2598516 | 90.10565975 | 104.1827557 | -0.397554018 |
| homeostatic | 9dpa | 8.320029809 | 31.74430212 | 20.03216596 | 1.93390984 |
| homeostatic | 9dpa | 69.87485748 | 65.24822253 | 67.56154 | -0.100869129 |
| homeostatic | 9dpa | 935.1777418 | 981.5152252 | 958.3464835 | 0.069761287 |
| homeostatic | 9dpa | 163.8882839 | 120.066422 | 141.9773529 | -0.450007539 |
| homeostatic | 9dpa | 28.45897929 | 24.33474645 | 26.39686287 | -0.216694949 |
| homeostatic | 9dpa | 2269.38488 | 2437.282843 | 2353.333861 | 0.103018096 |
| homeostatic | 9dpa | 10.8503345 | 41.3493229 | 26.0998287 | 1.931218182 |
| homeostatic | 9dpa | 1298.036874 | 1332.09366 | 1315.065267 | 0.038638166 |
| homeostatic | 9dpa | 86.31899222 | 92.72027886 | 89.51963554 | 0.104019611 |
| homeostatic | 9dpa | 11519.47196 | 9863.10879 | 10691.29037 | -0.224016566 |
| homeostatic | 9dpa | 295.2414598 | 349.9881362 | 322.614798 | 0.246284755 |
| homeostatic | 9dpa | 78.57698577 | 68.86032893 | 73.71865735 | -0.194899738 |
| homeostatic | 9dpa | 27.4552768 | 63.92880248 | 45.69203964 | 1.218558562 |
| homeostatic | 9dpa | 88.85970449 | 46.19613261 | 67.52791855 | -0.943148299 |
| homeostatic | 9dpa | 67.3022886 | 72.69298578 | 69.99763719 | 0.12224125 |
| homeostatic | 9dpa | 102.7883696 | 161.5977476 | 132.1930586 | 0.651927861 |
| homeostatic | 9dpa | 51.53585251 | 56.71538226 | 54.12561738 | 0.131145684 |
| homeostatic | 9dpa | 100.8164626 | 61.72374974 | 81.27010619 | -0.708811017 |
| homeostatic | 9dpa | 51.44628286 | 71.91260264 | 61.67944275 | 0.481564686 |
| homeostatic | 9dpa | 53.4472366 | 47.8477772 | 50.6475069 | -0.167815565 |
| homeostatic | 9dpa | 83.25262611 | 67.60903585 | 75.43083098 | -0.289940054 |
| homeostatic | 9dpa | 54.8535903 | 68.89228094 | 61.87293562 | 0.323121406 |
| homeostatic | 9dpa | 222.8073135 | 253.3328184 | 238.070066 | 0.18598402 |
| homeostatic | 9dpa | 26.43113803 | 62.64116775 | 44.53615289 | 1.245597791 |
| homeostatic | 9dpa | 36.93874788 | 18.24881977 | 27.59378383 | -1.015772225 |
| homeostatic | 9dpa | 42.01191636 | 33.32000933 | 37.66596284 | -0.329132136 |
| homeostatic | 9dpa | 52.36685248 | 63.93509357 | 58.15097303 | 0.287734454 |
| homeostatic | 9dpa | 2702.588691 | 2543.956625 | 2623.272658 | -0.087278705 |
| homeostatic | 9dpa | 299.6260357 | 181.1937283 | 240.409882 | -0.726517093 |
| homeostatic | 9dpa | 116.7964198 | 126.3785772 | 121.5874985 | 0.121010907 |
| homeostatic | 9dpa | 304.4257377 | 274.044119 | 289.2349283 | -0.15393407 |

| | | | | | |
|---|---|---|---|---|---|
| homeostatic | 9dpa | 24.7565329 | 46.72263376 | 35.73958333 | 0.915309448 |
| homeostatic | 9dpa | 11.04945957 | 42.07402301 | 26.56174129 | 1.927336889 |
| homeostatic | 9dpa | 31.48309981 | 78.27967952 | 54.88138966 | 1.313986379 |
| homeostatic | 9dpa | 61.82105465 | 54.55478631 | 58.18792048 | -0.176566496 |
| homeostatic | 9dpa | 15.00622956 | 27.94735985 | 21.4767947 | 0.896491459 |
| homeostatic | 9dpa | 6.755612401 | 25.72728151 | 16.24144696 | 1.929677827 |
| homeostatic | 9dpa | 200.3975126 | 99.66873432 | 150.0331235 | -1.008335614 |
| homeostatic | 9dpa | 164.2810377 | 267.9946931 | 216.1378654 | 0.705637989 |
| homeostatic | 9dpa | 1510.475411 | 1618.106573 | 1564.290992 | 0.099919969 |
| homeostatic | 9dpa | 41.87716709 | 21.73681179 | 31.80698944 | -0.942230925 |
| homeostatic | 9dpa | 17.91667528 | 33.90300544 | 25.90984036 | 0.918033342 |
| homeostatic | 9dpa | 39.59415877 | 93.8929682 | 66.74356349 | 1.245062843 |
| homeostatic | 9dpa | 140.9506963 | 159.2962466 | 150.1234714 | 0.178869804 |
| homeostatic | 9dpa | 59.68112509 | 53.58070401 | 56.63091455 | -0.162913468 |
| homeostatic | 9dpa | 39.55650917 | 44.09138988 | 41.82394953 | 0.164298443 |
| homeostatic | 9dpa | 40.13438877 | 31.70444198 | 35.91941538 | -0.348116608 |
| homeostatic | 9dpa | 32.00517566 | 40.57458206 | 36.28987886 | 0.334189485 |
| homeostatic | 9dpa | 86.66149025 | 76.53621157 | 81.59885091 | -0.17902374 |
| homeostatic | 9dpa | 32.48553971 | 61.05386531 | 46.76970251 | 0.90993763 |
| homeostatic | 9dpa | 980.1935652 | 909.9786358 | 945.0861005 | -0.10836699 |
| homeostatic | 9dpa | 36.01815667 | 15.19226226 | 25.60520946 | -1.243646028 |
| homeostatic | 9dpa | 282.7603399 | 303.585117 | 293.1727285 | 0.102493149 |
| homeostatic | 9dpa | 32.23641949 | 13.47730854 | 22.85686401 | -1.259895131 |
| homeostatic | 9dpa | 150.291536 | 161.3070982 | 155.7993171 | 0.101490106 |
| homeostatic | 9dpa | 114.1924535 | 132.0063883 | 123.0994209 | 0.201789125 |
| homeostatic | 9dpa | 15.33394389 | 44.33237742 | 29.83316066 | 1.529846604 |
| homeostatic | 9dpa | 28.09635953 | 44.92835841 | 36.51235897 | 0.674923183 |
| homeostatic | 9dpa | 55.47225922 | 23.7668716 | 39.61956541 | -1.224010467 |
| homeostatic | 9dpa | 27.90363654 | 22.84193496 | 25.37278575 | -0.267605723 |
| homeostatic | 9dpa | 13.35425785 | 31.78991825 | 22.57208805 | 1.253185962 |
| homeostatic | 9dpa | 26.30673119 | 13.44441505 | 19.87557312 | -0.962176046 |
| homeostatic | 9dpa | 23.55680939 | 38.32004945 | 30.93842942 | 0.702795099 |
| homeostatic | 9dpa | 47.05906396 | 12.43664184 | 29.7478529 | -1.920718258 |
| homeostatic | 9dpa | 6.990474421 | 26.56833778 | 16.7794061 | 1.924418876 |
| homeostatic | 9dpa | 251.8496898 | 192.6049252 | 222.2273075 | -0.387457431 |
| homeostatic | 9dpa | 22.21834796 | 11.55040037 | 16.88437416 | -0.94298048 |
| homeostatic | 9dpa | 133.5664471 | 215.0843041 | 174.3253756 | 0.687917535 |
| homeostatic | 9dpa | 78.58618577 | 88.39059599 | 83.48839088 | 0.175293485 |
| homeostatic | 9dpa | 86.802676 | 22.99350704 | 54.89809152 | -1.917234208 |
| homeostatic | 9dpa | 44.98223003 | 38.49873303 | 41.74048153 | -0.220319141 |
| homeostatic | 9dpa | 134.0689837 | 143.3169906 | 138.6929871 | 0.088461547 |
| homeostatic | 9dpa | 30.71469587 | 42.63450215 | 36.67459901 | 0.467996307 |
| homeostatic | 9dpa | 140.7729257 | 178.6248747 | 159.6989002 | 0.345426513 |
| homeostatic | 9dpa | 70.61378321 | 96.08283238 | 83.34830779 | 0.4410272 |
| homeostatic | 9dpa | 14.10194031 | 42.51865893 | 28.31029962 | 1.591748318 |

| | | | | | |
|---|---|---|---|---|---|
| homeostatic | 9dpa | 55.36742365 | 70.34838473 | 62.85790419 | 0.342865828 |
| homeostatic | 9dpa | 6529.64904 | 6768.439765 | 6649.044403 | 0.051745756 |
| homeostatic | 9dpa | 60.26738595 | 118.0497886 | 89.15858729 | 0.969452905 |
| homeostatic | 9dpa | 83.95659311 | 92.32051129 | 88.1385522 | 0.143801173 |
| homeostatic | 9dpa | 500.8043902 | 444.9676135 | 472.8860019 | -0.170031358 |
| homeostatic | 9dpa | 91.29226434 | 98.62669317 | 94.95947875 | 0.118018266 |
| homeostatic | 9dpa | 68.81092055 | 29.14921894 | 48.98006975 | -1.239359782 |
| homeostatic | 9dpa | 31.23661925 | 10.39462375 | 20.8156215 | -1.587479306 |
| homeostatic | 9dpa | 58.34808981 | 76.00172333 | 67.17490657 | 0.384708055 |
| homeostatic | 9dpa | 112.6596218 | 56.5187917 | 84.58920675 | -0.995334805 |
| homeostatic | 9dpa | 39.97750888 | 30.82836289 | 35.40293588 | -0.378261401 |
| homeostatic | 9dpa | 16.159731 | 37.55665165 | 26.85819132 | 1.21674914 |
| homeostatic | 9dpa | 158.9740059 | 182.334987 | 170.6544965 | 0.200022483 |
| homeostatic | 9dpa | 83.90337717 | 102.0853995 | 92.99438835 | 0.2825765 |
| homeostatic | 9dpa | 41.2608376 | 59.34298596 | 50.30191178 | 0.522682135 |
| homeostatic | 9dpa | 107.216065 | 53.17259502 | 80.19433002 | -1.012062553 |
| homeostatic | 9dpa | 118.4489443 | 137.0700857 | 127.759515 | 0.21133166 |
| homeostatic | 9dpa | 53.89161291 | 59.56681826 | 56.72921559 | 0.144422223 |
| homeostatic | 9dpa | 3058.277836 | 2875.040176 | 2966.659006 | -0.089336839 |
| homeostatic | 9dpa | 88.01280595 | 45.96734175 | 66.99007385 | -0.936321243 |
| homeostatic | 9dpa | 150.4944228 | 132.2267842 | 141.3606035 | -0.185868679 |
| homeostatic | 9dpa | 54.55178521 | 72.25981759 | 63.4058014 | 0.404408173 |
| homeostatic | 9dpa | 601.6684218 | 685.8727325 | 643.7705772 | 0.190267454 |
| homeostatic | 9dpa | 27.23313771 | 16.83490575 | 22.03402173 | -0.687061688 |
| homeostatic | 9dpa | 69.46452824 | 107.5953392 | 88.52993374 | 0.631656032 |
| homeostatic | 9dpa | 16.92531559 | 39.33487571 | 28.13009565 | 1.214474544 |
| homeostatic | 9dpa | 35.65554964 | 83.54862037 | 59.602085 | 1.22945798 |
| homeostatic | 9dpa | 70.43310776 | 52.66575706 | 61.54943241 | -0.423798235 |
| homeostatic | 9dpa | 22.09726058 | 26.66322944 | 24.38024501 | 0.271985013 |
| homeostatic | 9dpa | 27.85450452 | 22.33398932 | 25.09424692 | -0.306430208 |
| homeostatic | 9dpa | 73.32576481 | 85.53959045 | 79.43267763 | 0.22098753 |
| homeostatic | 9dpa | 20.29492574 | 76.52451777 | 48.40972176 | 1.913398555 |
| homeostatic | 9dpa | 1070.920746 | 933.5284146 | 1002.22458 | -0.198188395 |
| homeostatic | 9dpa | 256.9838612 | 244.3854192 | 250.6846402 | -0.078856548 |
| homeostatic | 9dpa | 68.34969196 | 131.8398696 | 100.0947808 | 0.948556746 |
| homeostatic | 9dpa | 495.8635672 | 399.6427311 | 447.7531492 | -0.311715891 |
| homeostatic | 9dpa | 22.72114095 | 34.51351664 | 28.6173288 | 0.603668463 |
| homeostatic | 9dpa | 42.3901631 | 18.43002718 | 30.41009514 | -1.203041274 |
| homeostatic | 9dpa | 170.3694822 | 182.6586714 | 176.5140768 | 0.101992813 |
| homeostatic | 9dpa | 31.96495145 | 37.22379224 | 34.59437185 | 0.202523123 |
| homeostatic | 9dpa | 39.80993044 | 52.56220457 | 46.1860675 | 0.399066236 |
| homeostatic | 9dpa | 101.0882995 | 52.23356971 | 76.66093462 | -0.952945989 |
| homeostatic | 9dpa | 384.1951313 | 330.0770148 | 357.1360731 | -0.218101839 |
| homeostatic | 9dpa | 70.38033636 | 57.40520807 | 63.89277221 | -0.290792648 |
| homeostatic | 9dpa | 93.89997114 | 106.3753319 | 100.1376515 | 0.179339027 |

| | | | | | |
|---|---|---|---|---|---|
| homeostatic | 9dpa | 49.16965272 | 38.64273894 | 43.90619583 | -0.341836532 |
| homeostatic | 9dpa | 49.45043627 | 43.46521099 | 46.45782363 | -0.184904637 |
| homeostatic | 9dpa | 32.49465806 | 25.43403998 | 28.96434902 | -0.358402621 |
| homeostatic | 9dpa | 79.63646863 | 89.23375342 | 84.43511102 | 0.166687441 |
| homeostatic | 9dpa | 34.65087999 | 29.35957853 | 32.00522926 | -0.254399193 |
| homeostatic | 9dpa | 68.43112919 | 35.88658979 | 52.15885949 | -0.932289001 |
| homeostatic | 9dpa | 951.2832903 | 807.1475951 | 879.2154427 | -0.236414895 |
| homeostatic | 9dpa | 22.89707981 | 18.12528578 | 20.51118279 | -0.341010663 |
| homeostatic | 9dpa | 168.9839533 | 59.74549848 | 114.3647259 | -1.500678182 |
| homeostatic | 9dpa | 13.07604414 | 49.21348453 | 31.14476434 | 1.912348828 |
| homeostatic | 9dpa | 163.4149967 | 137.8064653 | 150.610731 | -0.242746347 |
| homeostatic | 9dpa | 38.61019928 | 28.17463785 | 33.39241857 | -0.447984333 |
| homeostatic | 9dpa | 58.00428122 | 75.59510916 | 66.79969519 | 0.386955446 |
| homeostatic | 9dpa | 886.540628 | 815.2452981 | 850.892963 | -0.120708176 |
| homeostatic | 9dpa | 35.6521315 | 31.77752722 | 33.71482936 | -0.150496691 |
| homeostatic | 9dpa | 94.64406539 | 107.8666132 | 101.2553393 | 0.194031663 |
| homeostatic | 9dpa | 583.4494398 | 614.5999124 | 599.0246761 | 0.074263381 |
| homeostatic | 9dpa | 37.69409386 | 75.84310151 | 56.76859768 | 1.007800817 |
| homeostatic | 9dpa | 54.84826434 | 67.26344341 | 61.05585388 | 0.290357398 |
| homeostatic | 9dpa | 103.5687158 | 159.5908135 | 131.5797647 | 0.623393318 |
| homeostatic | 9dpa | 2985.63636 | 2854.468927 | 2920.052643 | -0.064463397 |
| homeostatic | 9dpa | 50.77116396 | 41.02424136 | 45.89770266 | -0.300483311 |
| homeostatic | 9dpa | 158.0702361 | 242.5846669 | 200.3274515 | 0.617877961 |
| homeostatic | 9dpa | 158.0702361 | 242.5846669 | 200.3274515 | 0.617877961 |
| homeostatic | 9dpa | 24.90389612 | 33.38527875 | 29.14458743 | 0.41639472 |
| homeostatic | 9dpa | 34.78481398 | 40.38743792 | 37.58612595 | 0.21970693 |
| homeostatic | 9dpa | 95.70922545 | 118.0911476 | 106.9001865 | 0.305174943 |
| homeostatic | 9dpa | 14.20644802 | 53.44372701 | 33.82508751 | 1.910357958 |
| homeostatic | 9dpa | 171.1046705 | 185.90793 | 178.5063002 | 0.125644826 |
| homeostatic | 9dpa | 31.03676098 | 35.06795073 | 33.05235585 | 0.163218227 |
| homeostatic | 9dpa | 31.50547058 | 8.375697564 | 19.94058407 | -1.912574105 |
| homeostatic | 9dpa | 241.2216182 | 259.4459773 | 250.3337978 | 0.108778063 |
| homeostatic | 9dpa | 51.96670304 | 67.59896586 | 59.78283445 | 0.374419175 |
| homeostatic | 9dpa | 42.51922688 | 27.26822207 | 34.89372448 | -0.64059461 |
| homeostatic | 9dpa | 41.24962498 | 62.91381288 | 52.08171893 | 0.606715749 |
| homeostatic | 9dpa | 22.04963805 | 29.33153368 | 25.69058586 | 0.397727224 |
| homeostatic | 9dpa | 46.40591584 | 38.69250335 | 42.5492096 | -0.26108441 |
| homeostatic | 9dpa | 32.70490514 | 49.53859802 | 41.12175158 | 0.595985985 |
| homeostatic | 9dpa | 64.78440353 | 51.24745146 | 58.01592749 | -0.345167132 |
| homeostatic | 9dpa | 180.8038622 | 211.4666862 | 196.1352742 | 0.223119019 |
| homeostatic | 9dpa | 92.13239467 | 59.48686937 | 75.80963202 | -0.629218199 |
| homeostatic | 9dpa | 92.13239467 | 59.48686937 | 75.80963202 | -0.629218199 |
| homeostatic | 9dpa | 307.965474 | 340.8081112 | 324.3867926 | 0.14315325 |
| homeostatic | 9dpa | 36.34264479 | 27.33766073 | 31.84015276 | -0.413507927 |
| homeostatic | 9dpa | 62.74573366 | 148.6101038 | 105.6779187 | 1.243533425 |

| | | | | | |
|---|---|---|---|---|---|
| homeostatic | 9dpa | 144.2406848 | 119.1003986 | 131.6705417 | -0.275499538 |
| homeostatic | 9dpa | 38.9317748 | 63.91583566 | 51.42380523 | 0.714300073 |
| homeostatic | 9dpa | 8.902838564 | 33.42540937 | 21.16412397 | 1.9103099 |
| homeostatic | 9dpa | 38.68066663 | 34.22728814 | 36.45397738 | -0.169177419 |
| homeostatic | 9dpa | 7.794937386 | 23.07014772 | 15.43254255 | 1.566194821 |
| homeostatic | 9dpa | 361.3479249 | 377.2923978 | 369.3201613 | 0.057337134 |
| homeostatic | 9dpa | 25.16390398 | 32.81645627 | 28.99018013 | 0.381780215 |
| homeostatic | 9dpa | 1192.051098 | 1251.94389 | 1221.997494 | 0.06992293 |
| homeostatic | 9dpa | 34.56923812 | 45.08067037 | 39.82495424 | 0.386585449 |
| homeostatic | 9dpa | 99.36395593 | 52.40276706 | 75.88336149 | -0.920968498 |
| homeostatic | 9dpa | 930.8491329 | 979.7339599 | 955.2915464 | 0.072211355 |
| homeostatic | 9dpa | 13.62952987 | 24.99172602 | 19.31062794 | 0.872988279 |
| homeostatic | 9dpa | 13.62952987 | 24.99172602 | 19.31062794 | 0.872988279 |
| homeostatic | 9dpa | 10036.94336 | 9717.122803 | 9877.033079 | -0.046643375 |
| homeostatic | 9dpa | 587.8620972 | 485.7829321 | 536.8225146 | -0.275593105 |
| homeostatic | 9dpa | 40.50236598 | 54.12589075 | 47.31412836 | 0.426504458 |
| homeostatic | 9dpa | 121.2748661 | 61.3491724 | 91.31201924 | -0.983437449 |
| homeostatic | 9dpa | 67.26728832 | 35.54420283 | 51.40574557 | -0.922046481 |
| homeostatic | 9dpa | 140.5366625 | 167.4491797 | 153.9929211 | 0.2549057 |
| homeostatic | 9dpa | 588.342593 | 555.62357 | 571.9830815 | -0.086587786 |
| homeostatic | 9dpa | 21.94986323 | 5.837607393 | 13.89373531 | -1.911590747 |
| homeostatic | 9dpa | 615.6304016 | 658.8646195 | 637.2475105 | 0.09829317 |
| homeostatic | 9dpa | 13.52995049 | 39.35959735 | 26.44477392 | 1.538748994 |
| homeostatic | 9dpa | 47.87329699 | 41.13890216 | 44.50609958 | -0.213921572 |
| homeostatic | 9dpa | 106.682468 | 122.7102755 | 114.6963718 | 0.207224062 |
| homeostatic | 9dpa | 72.48360279 | 59.16494189 | 65.82427234 | -0.296239653 |
| homeostatic | 9dpa | 47.76055602 | 93.26667301 | 70.51361452 | 0.966368368 |
| homeostatic | 9dpa | 27.51089933 | 64.77810774 | 46.14450354 | 1.233586067 |
| homeostatic | 9dpa | 82.30718899 | 101.3465986 | 91.82689381 | 0.29782112 |
| homeostatic | 9dpa | 47.99115815 | 53.85056022 | 50.92085919 | 0.170224999 |
| homeostatic | 9dpa | 120.1019596 | 75.84195387 | 97.97195674 | -0.662942147 |
| homeostatic | 9dpa | 783.0368416 | 679.243266 | 731.1400538 | -0.206094213 |
| homeostatic | 9dpa | 47.87578806 | 52.59612135 | 50.23595471 | 0.129845516 |
| homeostatic | 9dpa | 32.08729157 | 27.73005695 | 29.90867426 | -0.213895952 |
| homeostatic | 9dpa | 4153.244141 | 4420.320215 | 4286.782178 | 0.090440679 |
| homeostatic | 9dpa | 93.64917948 | 59.8931584 | 76.77116894 | -0.644609505 |
| homeostatic | 9dpa | 21.83182173 | 7.240027772 | 14.53592475 | -1.590705901 |
| homeostatic | 9dpa | 125.0995634 | 106.6811646 | 115.890364 | -0.223390142 |
| homeostatic | 9dpa | 42.37974257 | 72.03070452 | 57.20522354 | 0.764821958 |
| homeostatic | 9dpa | 42.82147833 | 22.93385337 | 32.87766585 | -0.900432595 |
| homeostatic | 9dpa | 155.868052 | 137.3348429 | 146.6014474 | -0.179654383 |
| homeostatic | 9dpa | 81.02422011 | 86.76926832 | 83.89674421 | 0.108302999 |
| homeostatic | 9dpa | 630.6032254 | 690.7807013 | 660.6919633 | 0.131790996 |
| homeostatic | 9dpa | 114.5114786 | 108.7996247 | 111.6555516 | -0.077149996 |
| homeostatic | 9dpa | 43.71288923 | 65.30931365 | 54.51110144 | 0.579189494 |

| | | | | | |
|---|---|---|---|---|---|
| homeostatic | 9dpa | 10.53870442 | 39.44027873 | 24.98949158 | 1.90478587 |
| homeostatic | 9dpa | 25.38387303 | 8.391108377 | 16.8874907 | -1.601756902 |
| homeostatic | 9dpa | 30.09984895 | 8.032209262 | 19.06602911 | -1.90603811 |
| homeostatic | 9dpa | 42.89204547 | 54.88786583 | 48.88995565 | 0.351016141 |
| homeostatic | 9dpa | 99.25553113 | 33.40942808 | 66.33247961 | -1.571167673 |
| homeostatic | 9dpa | 42.58651145 | 11.35372822 | 26.97011984 | -1.90346323 |
| homeostatic | 9dpa | 91.84877817 | 79.66123763 | 85.7550079 | -0.205029013 |
| homeostatic | 9dpa | 44.51121892 | 38.74844848 | 41.6298337 | -0.20610379 |
| homeostatic | 9dpa | 1232.801341 | 1308.606213 | 1270.703777 | 0.085343177 |
| homeostatic | 9dpa | 20.86920811 | 61.9419407 | 41.4055744 | 1.568866724 |
| homeostatic | 9dpa | 1014.802068 | 889.2079062 | 952.0049872 | -0.189550253 |
| homeostatic | 9dpa | 21.64792079 | 62.53310482 | 42.0905128 | 1.529033294 |
| homeostatic | 9dpa | 45.98791322 | 39.84612715 | 42.91702019 | -0.206129417 |
| homeostatic | 9dpa | 96.05038124 | 102.8114125 | 99.43089687 | 0.086926672 |
| homeostatic | 9dpa | 189.0152027 | 226.1806958 | 207.5979492 | 0.257060539 |
| homeostatic | 9dpa | 72.07849253 | 93.97343336 | 83.02596295 | 0.381517133 |
| homeostatic | 9dpa | 465.2079428 | 514.1589826 | 489.6834627 | 0.144338164 |
| homeostatic | 9dpa | 54.43875672 | 48.71996742 | 51.57936207 | -0.165327525 |
| homeostatic | 9dpa | 25.22979541 | 47.06818862 | 36.14899201 | 0.899107548 |
| homeostatic | 9dpa | 182.7911758 | 95.36005834 | 139.0756171 | -0.937604245 |
| homeostatic | 9dpa | 28.22113161 | 25.04164377 | 26.63138769 | -0.170567185 |
| homeostatic | 9dpa | 9.152032789 | 34.21619959 | 21.68411619 | 1.904005492 |
| homeostatic | 9dpa | 32.29033885 | 61.85854927 | 47.07444406 | 0.936705936 |
| homeostatic | 9dpa | 149.9176972 | 170.4621056 | 160.1899014 | 0.183899318 |
| homeostatic | 9dpa | 23.26553065 | 29.86921951 | 26.56737508 | 0.357307237 |
| homeostatic | 9dpa | 231.7894666 | 203.8833368 | 217.8364017 | -0.187659591 |
| homeostatic | 9dpa | 771.6389927 | 842.9581634 | 807.2985781 | 0.127594168 |
| homeostatic | 9dpa | 335.7008659 | 311.6505986 | 323.6757323 | -0.105807602 |
| homeostatic | 9dpa | 638.8840725 | 602.3010772 | 620.5925749 | -0.082428457 |
| homeostatic | 9dpa | 31.96930919 | 22.62320225 | 27.29625572 | -0.497996858 |
| homeostatic | 9dpa | 21.83986895 | 5.837607393 | 13.83873817 | -1.905234177 |
| homeostatic | 9dpa | 27.10282149 | 11.80809513 | 19.45545831 | -1.192322058 |
| homeostatic | 9dpa | 82.24291504 | 72.59124095 | 77.41707799 | -0.179427048 |
| homeostatic | 9dpa | 18.59939103 | 4.961070427 | 11.78023073 | -1.906581367 |
| homeostatic | 9dpa | 170.241902 | 158.025354 | 164.133628 | -0.110384173 |
| homeostatic | 9dpa | 53.96250639 | 28.41452106 | 41.18851372 | -0.922831846 |
| homeostatic | 9dpa | 30.45235566 | 45.3901644 | 37.92126003 | 0.577856552 |
| homeostatic | 9dpa | 25.05013375 | 38.60190797 | 31.82602086 | 0.62484719 |
| homeostatic | 9dpa | 88.69680431 | 110.3381238 | 99.51746406 | 0.316646762 |
| homeostatic | 9dpa | 267.132361 | 280.9003428 | 274.0163519 | 0.068110608 |
| homeostatic | 9dpa | 7.441472771 | 27.8319588 | 17.63671578 | 1.901506973 |
| homeostatic | 9dpa | 401.9230689 | 227.7217022 | 314.8223855 | -0.819322133 |
| homeostatic | 9dpa | 24.61452319 | 46.14616809 | 35.38034564 | 0.903487348 |
| homeostatic | 9dpa | 63.28702751 | 17.00520415 | 40.14611583 | -1.896429831 |
| homeostatic | 9dpa | 163.6867982 | 178.6490919 | 171.1679451 | 0.128732567 |

| | | | | | |
|---|---|---|---|---|---|
| homeostatic | 9dpa | 178.3758877 | 140.5860306 | 159.4809592 | -0.344463378 |
| homeostatic | 9dpa | 62.84151072 | 98.31489896 | 80.57820484 | 0.645161475 |
| homeostatic | 9dpa | 217.3731119 | 197.3674447 | 207.3702783 | -0.142288426 |
| homeostatic | 9dpa | 91.78005275 | 68.26629609 | 80.02317442 | -0.423567718 |
| homeostatic | 9dpa | 76.06326499 | 66.11637407 | 71.08981953 | -0.204864362 |
| homeostatic | 9dpa | 49.74294833 | 68.23360009 | 58.98827421 | 0.453299854 |
| homeostatic | 9dpa | 116.2539563 | 96.58731843 | 106.4206374 | -0.263902809 |
| homeostatic | 9dpa | 22.09501877 | 49.92772291 | 36.01137084 | 1.175914411 |
| homeostatic | 9dpa | 45.92270837 | 40.51786445 | 43.22028641 | -0.167815578 |
| homeostatic | 9dpa | 42.81581428 | 72.81773789 | 57.81677608 | 0.767252932 |
| homeostatic | 9dpa | 24.04134644 | 45.61944659 | 34.83039652 | 0.924401598 |
| homeostatic | 9dpa | 357.210193 | 407.5897291 | 382.3999611 | 0.187826972 |
| homeostatic | 9dpa | 46.59342456 | 12.52079679 | 29.55711067 | -1.895820078 |
| homeostatic | 9dpa | 40.33721226 | 13.73395558 | 27.03558392 | -1.552898986 |
| homeostatic | 9dpa | 46.08762283 | 107.9168609 | 77.00224187 | 1.228178824 |
| homeostatic | 9dpa | 44.6143188 | 15.10215364 | 29.85823622 | -1.564516069 |
| homeostatic | 9dpa | 63.38396314 | 17.03059234 | 40.20727774 | -1.893531396 |
| homeostatic | 9dpa | 63.42772247 | 54.34553193 | 58.8866272 | -0.219350105 |
| homeostatic | 9dpa | 91.59517563 | 56.95623858 | 74.27570711 | -0.684731192 |
| homeostatic | 9dpa | 94.06650423 | 109.977425 | 102.0219646 | 0.223885382 |
| homeostatic | 9dpa | 131.9652225 | 95.34915107 | 113.6571868 | -0.469689875 |
| homeostatic | 9dpa | 55.00080574 | 19.03419143 | 37.01749859 | -1.52760454 |
| homeostatic | 9dpa | 52.19577214 | 22.34835818 | 37.27206516 | -1.224893361 |
| homeostatic | 9dpa | 35.1444137 | 39.08825784 | 37.11633577 | 0.159642072 |
| homeostatic | 9dpa | 239.8621557 | 150.7752119 | 195.3186838 | -0.669498856 |
| homeostatic | 9dpa | 54.92792881 | 35.16296004 | 45.04544443 | -0.636630332 |
| homeostatic | 9dpa | 113.9601027 | 128.6913597 | 121.3257312 | 0.176555332 |
| homeostatic | 9dpa | 30.8311896 | 59.54899523 | 45.19009242 | 0.949602717 |
| homeostatic | 9dpa | 56.5503094 | 51.5184676 | 54.0343885 | -0.127551111 |
| homeostatic | 9dpa | 100.2918758 | 124.6547318 | 112.4733038 | 0.31496022 |
| homeostatic | 9dpa | 23.17079248 | 7.64209754 | 15.40644501 | -1.602328402 |
| homeostatic | 9dpa | 61.91504268 | 37.83006166 | 49.87255217 | -0.711974986 |
| homeostatic | 9dpa | 206.2807646 | 159.6123866 | 182.9465756 | -0.367666536 |
| homeostatic | 9dpa | 43.93192704 | 58.63876017 | 51.28534361 | 0.414380385 |
| homeostatic | 9dpa | 28.79258963 | 33.99263848 | 31.39261406 | 0.240911444 |
| homeostatic | 9dpa | 43.06197856 | 11.61273191 | 27.33735524 | -1.893790926 |
| homeostatic | 9dpa | 143.9777781 | 151.4497501 | 147.7137641 | 0.073921613 |
| homeostatic | 9dpa | 85.58056355 | 53.59760265 | 69.5890831 | -0.673870458 |
| homeostatic | 9dpa | 55.10486543 | 62.84355348 | 58.97420946 | 0.182762313 |
| homeostatic | 9dpa | 20.16133115 | 32.6531695 | 26.40725032 | 0.695947869 |
| homeostatic | 9dpa | 112.3411006 | 118.8975819 | 115.6193413 | 0.082353831 |
| homeostatic | 9dpa | 137.2942587 | 89.88562296 | 113.5899408 | -0.610575647 |
| homeostatic | 9dpa | 90.79528929 | 72.69958253 | 81.74743591 | -0.322481316 |
| homeostatic | 9dpa | 866.9403361 | 464.2858941 | 665.6131151 | -0.901109802 |
| homeostatic | 9dpa | 3014.690673 | 2833.854687 | 2924.27268 | -0.089879733 |

| | | | | | |
|---|---|---|---|---|---|
| homeostatic | 9dpa | 53.89976527 | 22.82034967 | 38.36005747 | -1.241276154 |
| homeostatic | 9dpa | 44.92762717 | 19.39549261 | 32.16155989 | -1.208786434 |
| homeostatic | 9dpa | 98.18854728 | 75.75203569 | 86.97029149 | -0.3680582 |
| homeostatic | 9dpa | 69.30154727 | 44.9080296 | 57.10478843 | -0.623861134 |
| homeostatic | 9dpa | 69.43187574 | 74.38089542 | 71.90638558 | 0.103261438 |
| homeostatic | 9dpa | 44.86893143 | 38.83153401 | 41.85023272 | -0.202702986 |
| homeostatic | 9dpa | 22.87935042 | 28.40707404 | 25.64321223 | 0.325229618 |
| homeostatic | 9dpa | 81.38296718 | 59.20752604 | 70.29524661 | -0.46174799 |
| homeostatic | 9dpa | 35.07081122 | 22.65618063 | 28.86349592 | -0.628905366 |
| homeostatic | 9dpa | 139.5542165 | 99.67287061 | 119.6135436 | -0.48600583 |
| homeostatic | 9dpa | 21.07740885 | 48.29462125 | 34.68601505 | 1.196942198 |
| homeostatic | 9dpa | 39.47142573 | 17.41428993 | 28.44285783 | -1.176090904 |
| homeostatic | 9dpa | 11.40292418 | 26.07763282 | 18.7402785 | 1.191063881 |
| homeostatic | 9dpa | 344.1798359 | 296.7458628 | 320.4628494 | -0.212067437 |
| homeostatic | 9dpa | 25.43672785 | 39.33191466 | 32.38432125 | 0.623390503 |
| homeostatic | 9dpa | 88.02194303 | 30.1092174 | 59.06558021 | -1.547592492 |
| homeostatic | 9dpa | 212.8444394 | 168.6144188 | 190.7294291 | -0.335715496 |
| homeostatic | 9dpa | 26.33876129 | 30.87491882 | 28.60684006 | 0.235851328 |
| homeostatic | 9dpa | 74.63726107 | 206.6925379 | 140.6648995 | 1.469399385 |
| homeostatic | 9dpa | 82.02962842 | 93.6788338 | 87.85423111 | 0.181955465 |
| homeostatic | 9dpa | 52.43541547 | 79.18095222 | 65.80818385 | 0.593996674 |
| homeostatic | 9dpa | 363.5355689 | 378.5823809 | 371.0589749 | 0.05524224 |
| homeostatic | 9dpa | 892.8564345 | 935.4691165 | 914.1627755 | 0.065842502 |
| homeostatic | 9dpa | 899.4871261 | 1046.832503 | 973.1598145 | 0.218958431 |
| homeostatic | 9dpa | 31.31400422 | 10.65997872 | 20.98699147 | -1.555826881 |
| homeostatic | 9dpa | 132.3018671 | 68.96568442 | 100.6337757 | -0.939130023 |
| homeostatic | 9dpa | 78.71674255 | 73.89677956 | 76.30676105 | -0.105450969 |
| homeostatic | 9dpa | 67.24486922 | 85.09894917 | 76.17190919 | 0.345770591 |
| homeostatic | 9dpa | 27.54469231 | 33.13153975 | 30.33811603 | 0.275886916 |
| homeostatic | 9dpa | 12.79783044 | 37.42114929 | 25.10948986 | 1.549983485 |
| homeostatic | 9dpa | 28.67429929 | 24.27003522 | 26.47216725 | -0.240211643 |
| homeostatic | 9dpa | 60.34913285 | 50.44172918 | 55.39543102 | -0.257701604 |
| homeostatic | 9dpa | 222.7579314 | 199.9317799 | 211.3448556 | -0.153881933 |
| homeostatic | 9dpa | 157.3297545 | 81.16802601 | 119.2488903 | -0.955677002 |
| homeostatic | 9dpa | 31.75931185 | 50.96832906 | 41.36382045 | 0.681988021 |
| homeostatic | 9dpa | 459.1179039 | 421.7523261 | 440.435115 | -0.119957202 |
| homeostatic | 9dpa | 81.17738073 | 58.33625483 | 69.75681778 | -0.478617117 |
| homeostatic | 9dpa | 15.44815949 | 29.14731625 | 22.29773787 | 0.914142783 |
| homeostatic | 9dpa | 40.46246682 | 21.71401421 | 31.08824051 | -0.897402829 |
| homeostatic | 9dpa | 1125.361894 | 1057.549042 | 1091.455468 | -0.088174254 |
| homeostatic | 9dpa | 52.049072 | 27.32983997 | 39.68945598 | -0.929717378 |
| homeostatic | 9dpa | 60.83584442 | 16.50230324 | 38.66907383 | -1.884429426 |
| homeostatic | 9dpa | 30.03050107 | 36.70970024 | 33.37010065 | 0.299015771 |
| homeostatic | 9dpa | 61.74220987 | 16.69665915 | 39.21943451 | -1.884333757 |
| homeostatic | 9dpa | 123.1455164 | 144.922248 | 134.0338822 | 0.234443025 |

| | | | | | |
|---|---|---|---|---|---|
| homeostatic | 9dpa | 1612.645138 | 1841.213116 | 1726.929127 | 0.190666486 |
| homeostatic | 9dpa | 70.1698343 | 61.43016865 | 65.80000148 | -0.189906153 |
| homeostatic | 9dpa | 51.84095357 | 40.12535592 | 45.98315475 | -0.371873116 |
| homeostatic | 9dpa | 248.2088226 | 292.9638701 | 270.5863463 | 0.239408753 |
| homeostatic | 9dpa | 40.07351057 | 29.68075418 | 34.87713237 | -0.427405391 |
| homeostatic | 9dpa | 150.7868398 | 144.2916714 | 147.5392556 | -0.071992784 |
| homeostatic | 9dpa | 38.38002881 | 16.72767261 | 27.55385071 | -1.201522574 |
| homeostatic | 9dpa | 1516.324757 | 1458.622928 | 1487.473843 | -0.055210049 |
| homeostatic | 9dpa | 164.6937927 | 131.9812045 | 148.3374986 | -0.322010911 |
| homeostatic | 9dpa | 45.13295186 | 55.27295928 | 50.20295557 | 0.29750817 |
| homeostatic | 9dpa | 88.32276029 | 106.4922281 | 97.40749419 | 0.263415291 |
| homeostatic | 9dpa | 26.4038869 | 13.81920621 | 20.11154656 | -0.928591035 |
| homeostatic | 9dpa | 46.23248201 | 90.22744839 | 68.2299652 | 0.96451454 |
| homeostatic | 9dpa | 46.23248201 | 90.22744839 | 68.2299652 | 0.96451454 |
| homeostatic | 9dpa | 84.90744002 | 36.69900102 | 60.80322052 | -1.20852957 |
| homeostatic | 9dpa | 4224.141326 | 4052.883449 | 4138.512388 | -0.059245536 |
| homeostatic | 9dpa | 123.8015987 | 145.0379401 | 134.4197694 | 0.226767099 |
| homeostatic | 9dpa | 403.7516844 | 481.9726687 | 442.8621765 | 0.254610836 |
| homeostatic | 9dpa | 49.48835084 | 45.27470522 | 47.38152803 | -0.139921657 |
| homeostatic | 9dpa | 44.92816097 | 165.3104443 | 105.1193027 | 1.879729133 |
| homeostatic | 9dpa | 699.5820593 | 605.0573729 | 652.3197161 | -0.208598432 |
| homeostatic | 9dpa | 44.98885972 | 78.74055208 | 61.8647059 | 0.805566444 |
| homeostatic | 9dpa | 130.0913437 | 97.89128579 | 113.9913147 | -0.410000436 |
| homeostatic | 9dpa | 421.9516107 | 406.6279667 | 414.2897887 | -0.045879839 |
| homeostatic | 9dpa | 75.22253804 | 57.15215347 | 66.18734576 | -0.394506461 |
| homeostatic | 9dpa | 75.73143112 | 83.27011861 | 79.50077487 | 0.127456405 |
| homeostatic | 9dpa | 81.0898618 | 72.89077541 | 76.9903186 | -0.164401946 |
| homeostatic | 9dpa | 51.74774915 | 190.3051521 | 121.0264506 | 1.878807015 |
| homeostatic | 9dpa | 138.0174268 | 146.565406 | 142.2914164 | 0.086335297 |
| homeostatic | 9dpa | 73.24872328 | 46.92741766 | 60.08807047 | -0.641181459 |
| homeostatic | 9dpa | 163.5908562 | 258.2223837 | 210.9066199 | 0.658601068 |
| homeostatic | 9dpa | 113.1884397 | 120.4810798 | 116.8347598 | 0.086511505 |
| homeostatic | 9dpa | 99.7753288 | 105.2934547 | 102.5343917 | 0.080222708 |
| homeostatic | 9dpa | 131.1648354 | 148.5737149 | 139.8692752 | 0.183220647 |
| homeostatic | 9dpa | 466.2678113 | 483.4037936 | 474.8358024 | 0.046177773 |
| homeostatic | 9dpa | 50.66709301 | 186.2597534 | 118.4634232 | 1.878253595 |
| homeostatic | 9dpa | 26.69384096 | 61.97671889 | 44.33527992 | 1.214851689 |
| homeostatic | 9dpa | 73.87272299 | 90.34164855 | 82.10718577 | 0.288645856 |
| homeostatic | 9dpa | 12.53510148 | 28.22789464 | 20.38149806 | 1.168948904 |
| homeostatic | 9dpa | 57.33538831 | 110.854474 | 84.09493113 | 0.950399646 |
| homeostatic | 9dpa | 77.18776048 | 119.5391804 | 98.36347046 | 0.63142786 |
| homeostatic | 9dpa | 550.7407189 | 519.2954449 | 535.0180819 | -0.084778389 |
| homeostatic | 9dpa | 156.0190702 | 180.3786346 | 168.1988524 | 0.209044765 |
| homeostatic | 9dpa | 56.85211595 | 48.95079228 | 52.90145411 | -0.222530458 |
| homeostatic | 9dpa | 43.40741851 | 27.19960991 | 35.30351421 | -0.676075247 |

| | | | | | |
|---|---|---|---|---|---|
| homeostatic | 9dpa | 154.0640314 | 187.7196106 | 170.891821 | 0.284719537 |
| homeostatic | 9dpa | 72.73218946 | 89.46024541 | 81.09621744 | 0.296534739 |
| homeostatic | 9dpa | 234.5455944 | 220.9573603 | 227.7514774 | -0.090421284 |
| homeostatic | 9dpa | 174.7248522 | 144.0411442 | 159.3829982 | -0.277297222 |
| homeostatic | 9dpa | 123.2473984 | 99.33318358 | 111.290291 | -0.316283385 |
| homeostatic | 9dpa | 306.6377705 | 352.7004236 | 329.6690971 | 0.203082764 |
| homeostatic | 9dpa | 32.42828405 | 25.85017912 | 29.13923159 | -0.314089847 |
| homeostatic | 9dpa | 1734.635078 | 1809.866541 | 1772.25081 | 0.062539593 |
| homeostatic | 9dpa | 47.3602892 | 16.17166538 | 31.76597729 | -1.550969613 |
| homeostatic | 9dpa | 102.252571 | 94.55411947 | 98.40334522 | -0.119197688 |
| homeostatic | 9dpa | 24.782907 | 47.42857001 | 36.10573851 | 0.938470969 |
| homeostatic | 9dpa | 386.9228799 | 412.0976425 | 399.5102612 | 0.092820588 |
| homeostatic | 9dpa | 30.7197811 | 36.36105547 | 33.54041828 | 0.244023649 |
| homeostatic | 9dpa | 21.49654823 | 7.240027772 | 14.368288 | -1.568686557 |
| homeostatic | 9dpa | 11.07785506 | 26.05245048 | 18.56515277 | 1.232951055 |
| homeostatic | 9dpa | 959.3967299 | 1034.984692 | 997.1907112 | 0.10929094 |
| homeostatic | 9dpa | 106.1425382 | 99.08548084 | 102.6140095 | -0.103463875 |
| homeostatic | 9dpa | 71.56480796 | 77.38793382 | 74.47637089 | 0.111247609 |
| homeostatic | 9dpa | 96.57434084 | 86.13531904 | 91.35482994 | -0.164136169 |
| homeostatic | 9dpa | 22.09961177 | 35.40890048 | 28.75425613 | 0.683351751 |
| homeostatic | 9dpa | 309.7049369 | 329.056438 | 319.3806875 | 0.082004109 |
| homeostatic | 9dpa | 100.100877 | 82.87543915 | 91.4881581 | -0.269635213 |
| homeostatic | 9dpa | 49.11906654 | 60.87584388 | 54.99745521 | 0.31397325 |
| homeostatic | 9dpa | 60.21027123 | 50.42290096 | 55.3165861 | -0.262151082 |
| homeostatic | 9dpa | 2531.183778 | 2432.196412 | 2481.690095 | -0.057107369 |
| homeostatic | 9dpa | 120.0867676 | 144.9476604 | 132.517214 | 0.270459814 |
| homeostatic | 9dpa | 97.32945418 | 76.16467573 | 86.74706495 | -0.353427243 |
| homeostatic | 9dpa | 55.88732864 | 68.03314287 | 61.96023575 | 0.287348911 |
| homeostatic | 9dpa | 138.6528631 | 60.4242261 | 99.53854459 | -1.197619483 |
| homeostatic | 9dpa | 207.5997991 | 184.9543426 | 196.2770709 | -0.164075933 |
| homeostatic | 9dpa | 78.06889307 | 67.98990195 | 73.02939751 | -0.186789047 |
| homeostatic | 9dpa | 424.3131379 | 451.7707092 | 438.0419235 | 0.091322428 |
| homeostatic | 9dpa | 221.0870035 | 209.4424255 | 215.2647145 | -0.071340963 |
| homeostatic | 9dpa | 45.74618232 | 50.47259041 | 48.10938637 | 0.130539833 |
| homeostatic | 9dpa | 22.26451922 | 33.96034674 | 28.11243298 | 0.610604238 |
| homeostatic | 9dpa | 32.92655541 | 50.77665808 | 41.85160674 | 0.627745597 |
| homeostatic | 9dpa | 4209.660093 | 4419.071497 | 4314.365795 | 0.070212829 |
| homeostatic | 9dpa | 248.7294607 | 213.05564 | 230.8925504 | -0.222534973 |
| homeostatic | 9dpa | 258.9291048 | 330.8573976 | 294.8932512 | 0.353115743 |
| homeostatic | 9dpa | 74.12433564 | 67.00998365 | 70.56715965 | -0.140973081 |
| homeostatic | 9dpa | 54.80809991 | 200.4021876 | 127.6051438 | 1.870573696 |
| homeostatic | 9dpa | 54.95476858 | 42.13501423 | 48.54489141 | -0.38361267 |
| homeostatic | 9dpa | 76.22552247 | 66.77690697 | 71.50121472 | -0.185579526 |
| homeostatic | 9dpa | 138.9479647 | 117.0596563 | 128.0038105 | -0.247501265 |
| homeostatic | 9dpa | 26.60890263 | 97.38282232 | 61.99586248 | 1.871307741 |

| | | | | | |
|---|---|---|---|---|---|
| homeostatic | 9dpa | 59.79524726 | 70.81004263 | 65.30264495 | 0.236645543 |
| homeostatic | 9dpa | 60.47426652 | 95.07329874 | 77.77378263 | 0.650756529 |
| homeostatic | 9dpa | 32.68657608 | 28.60749089 | 30.64703349 | -0.211583237 |
| homeostatic | 9dpa | 100.8123422 | 83.07169723 | 91.94201973 | -0.274808889 |
| homeostatic | 9dpa | 34.46488848 | 38.96843491 | 36.7166617 | 0.177064131 |
| homeostatic | 9dpa | 122.3330296 | 93.78531587 | 108.0591727 | -0.384995654 |
| homeostatic | 9dpa | 292.9765933 | 241.4319894 | 267.2042914 | -0.277782818 |
| homeostatic | 9dpa | 4975.749438 | 4499.415409 | 4737.582423 | -0.14491352 |
| homeostatic | 9dpa | 44.35072455 | 35.43784019 | 39.89428237 | -0.323585777 |
| homeostatic | 9dpa | 336.2265889 | 384.1290036 | 360.1777962 | 0.193244117 |
| homeostatic | 9dpa | 36.64451481 | 45.5862052 | 41.11536 | 0.316946692 |
| homeostatic | 9dpa | 147.839515 | 135.7759391 | 141.807727 | -0.124234455 |
| homeostatic | 9dpa | 13.03471337 | 47.66758255 | 30.35114796 | 1.871690496 |
| homeostatic | 9dpa | 95.54045983 | 32.64763888 | 64.09404936 | -1.55013137 |
| homeostatic | 9dpa | 28.15195904 | 21.97399518 | 25.06297711 | -0.354945731 |
| homeostatic | 9dpa | 26.26421072 | 14.05941673 | 20.16181373 | -0.898988674 |
| homeostatic | 9dpa | 86.25211426 | 44.82586823 | 65.53899124 | -0.945037628 |
| homeostatic | 9dpa | 25.15642447 | 19.60676742 | 22.38159595 | -0.356896818 |
| homeostatic | 9dpa | 11.26325937 | 21.76672045 | 16.51498991 | 0.950348366 |
| homeostatic | 9dpa | 29032.3089 | 27010.20727 | 28021.25808 | -0.104150902 |
| homeostatic | 9dpa | 94.73628218 | 49.5176214 | 72.12695179 | -0.937264224 |
| homeostatic | 9dpa | 59.97770023 | 72.21662306 | 66.09716165 | 0.25966803 |
| homeostatic | 9dpa | 93.86256081 | 104.3085139 | 99.08553734 | 0.156480309 |
| homeostatic | 9dpa | 43.02645292 | 14.92677202 | 28.97661247 | -1.528556381 |
| homeostatic | 9dpa | 13.91068526 | 39.29327509 | 26.60198017 | 1.499789209 |
| homeostatic | 9dpa | 14.18889896 | 51.83670796 | 33.01280346 | 1.869529334 |
| homeostatic | 9dpa | 26.11085028 | 31.39121894 | 28.75103461 | 0.264966622 |
| homeostatic | 9dpa | 101.1459486 | 93.0308372 | 97.08839291 | -0.129600655 |
| homeostatic | 9dpa | 89.26942159 | 96.05511667 | 92.66226913 | 0.114667802 |
| homeostatic | 9dpa | 37.58238086 | 71.8130081 | 54.69769448 | 0.932566153 |
| homeostatic | 9dpa | 511.578371 | 576.5268492 | 544.0526101 | 0.171834161 |
| homeostatic | 9dpa | 59.98172723 | 76.27277754 | 68.12725238 | 0.343685086 |
| homeostatic | 9dpa | 306.523566 | 334.8392667 | 320.6814163 | 0.129914409 |
| homeostatic | 9dpa | 46.77888285 | 51.3067202 | 49.04280153 | 0.142476665 |
| homeostatic | 9dpa | 882.7813192 | 910.9561267 | 896.8687229 | 0.043386021 |
| homeostatic | 9dpa | 100.3684752 | 83.43878521 | 91.90363021 | -0.272667172 |
| homeostatic | 9dpa | 46.78750179 | 24.58858587 | 35.68804383 | -0.924365975 |
| homeostatic | 9dpa | 468.0369134 | 411.7840469 | 439.9104801 | -0.184675442 |
| homeostatic | 9dpa | 105.5674817 | 161.1915911 | 133.3795364 | 0.61134598 |
| homeostatic | 9dpa | 70.5021866 | 111.9678914 | 91.235039 | 0.667332908 |
| homeostatic | 9dpa | 64.65904589 | 17.6984587 | 41.17875229 | -1.866795601 |
| homeostatic | 9dpa | 37.56698364 | 22.58627797 | 30.07663081 | -0.731201135 |
| homeostatic | 9dpa | 380.0743421 | 355.7542127 | 367.9142774 | -0.099005929 |
| homeostatic | 9dpa | 2080.646809 | 2164.748349 | 2122.697579 | 0.058513334 |
| homeostatic | 9dpa | 54.23687471 | 61.33781909 | 57.7873469 | 0.173529724 |

| | | | | | |
|---|---|---|---|---|---|
| homeostatic | 9dpa | 29.19891107 | 22.55486367 | 25.87688737 | -0.382200082 |
| homeostatic | 9dpa | 223.1251706 | 211.535534 | 217.3303523 | -0.075802883 |
| homeostatic | 9dpa | 296.6372169 | 271.9753859 | 284.3063014 | -0.127071105 |
| homeostatic | 9dpa | 4250.472718 | 4952.719343 | 4601.596031 | 0.22042715 |
| homeostatic | 9dpa | 17.3427634 | 24.72542243 | 21.03409291 | 0.499445403 |
| homeostatic | 9dpa | 2494.985339 | 2562.59571 | 2528.790525 | 0.039473004 |
| homeostatic | 9dpa | 28.16014985 | 63.98253059 | 46.07134022 | 1.185352404 |
| homeostatic | 9dpa | 281.1271593 | 326.6875634 | 303.9073614 | 0.216065248 |
| homeostatic | 9dpa | 3004.029338 | 3236.269726 | 3120.149532 | 0.108068884 |
| homeostatic | 9dpa | 58.74512 | 53.46252777 | 56.10382388 | -0.142442649 |
| homeostatic | 9dpa | 320.6121935 | 371.3943025 | 346.003248 | 0.213111996 |
| homeostatic | 9dpa | 128.2187817 | 90.65227537 | 109.4355285 | -0.504702735 |
| homeostatic | 9dpa | 231.3572624 | 210.1886986 | 220.7729805 | -0.133057976 |
| homeostatic | 9dpa | 14.78548622 | 27.41152875 | 21.09850749 | 0.893579021 |
| homeostatic | 9dpa | 169.3915702 | 135.8268706 | 152.6092204 | -0.322783172 |
| homeostatic | 9dpa | 85.1834407 | 118.0435745 | 101.6135076 | 0.468972155 |
| homeostatic | 9dpa | 69.79614221 | 56.01571162 | 62.90592691 | -0.323931361 |
| homeostatic | 9dpa | 65.89024917 | 56.82250791 | 61.35637854 | -0.215941623 |
| homeostatic | 9dpa | 32.4015622 | 8.883315598 | 20.6424389 | -1.867650019 |
| homeostatic | 9dpa | 10.37296204 | 37.87652304 | 24.12474254 | 1.866824977 |
| homeostatic | 9dpa | 275.391793 | 249.7082091 | 262.5500011 | -0.145056544 |
| homeostatic | 9dpa | 34.0028526 | 25.15722162 | 29.58003711 | -0.446558025 |
| homeostatic | 9dpa | 62.72079318 | 70.8064334 | 66.76361329 | 0.180190016 |
| homeostatic | 9dpa | 30.95163638 | 24.64528243 | 27.79845941 | -0.310715351 |
| homeostatic | 9dpa | 197.8955706 | 219.1243092 | 208.5099399 | 0.143768685 |
| homeostatic | 9dpa | 158.7980118 | 170.9037642 | 164.850888 | 0.103747191 |
| homeostatic | 9dpa | 4536.607496 | 4706.119475 | 4621.363486 | 0.052724857 |
| homeostatic | 9dpa | 248.0472487 | 259.5932023 | 253.8202255 | 0.070371301 |
| homeostatic | 9dpa | 40.02609044 | 47.0713579 | 43.54872417 | 0.246570036 |
| homeostatic | 9dpa | 67.56472366 | 52.11251673 | 59.83862019 | -0.374742536 |
| homeostatic | 9dpa | 31.50574934 | 13.90799151 | 22.70687043 | -1.173994216 |
| homeostatic | 9dpa | 36.01839576 | 9.898551667 | 22.95847371 | -1.864352629 |
| homeostatic | 9dpa | 26.98616821 | 39.91217006 | 33.44916914 | 0.562089815 |
| homeostatic | 9dpa | 100.6650997 | 75.21802783 | 87.94156379 | -0.422627254 |
| homeostatic | 9dpa | 2325.639204 | 2435.95106 | 2380.795132 | 0.067346704 |
| homeostatic | 9dpa | 64.24995428 | 28.33469567 | 46.29232497 | -1.179480115 |
| homeostatic | 9dpa | 288.6383708 | 313.2525035 | 300.9454372 | 0.118345755 |
| homeostatic | 9dpa | 134.2257486 | 58.10437385 | 96.16506123 | -1.206166461 |
| homeostatic | 9dpa | 243.1004089 | 232.5931812 | 237.8467951 | -0.066606985 |
| homeostatic | 9dpa | 61.91030214 | 77.24726059 | 69.57878137 | 0.314468611 |
| homeostatic | 9dpa | 540.8282862 | 472.1858581 | 506.5070721 | -0.197148346 |
| homeostatic | 9dpa | 97.78723876 | 58.00143767 | 77.89433822 | -0.753103871 |
| homeostatic | 9dpa | 143.6955366 | 136.6426557 | 140.1690961 | -0.084445882 |
| homeostatic | 9dpa | 90.77690685 | 112.0920171 | 101.434462 | 0.306373495 |
| homeostatic | 9dpa | 419.1049539 | 391.1547051 | 405.1298295 | -0.09773301 |

| | | | | | |
|---|---|---|---|---|---|
| homeostatic | 9dpa | 88.71469229 | 98.41722591 | 93.5659591 | 0.146634137 |
| homeostatic | 9dpa | 22.07879211 | 16.71736731 | 19.39807971 | -0.394529017 |
| homeostatic | 9dpa | 32.78307348 | 60.93437352 | 46.8587235 | 0.893663426 |
| homeostatic | 9dpa | 36.51168168 | 47.50662828 | 42.00915498 | 0.377442194 |
| homeostatic | 9dpa | 39.57195277 | 62.27495776 | 50.92345527 | 0.652252478 |
| homeostatic | 9dpa | 255.0122583 | 267.8494234 | 261.4308409 | 0.070507074 |
| homeostatic | 9dpa | 73.662668 | 25.36465127 | 49.51365963 | -1.540284448 |
| homeostatic | 9dpa | 721.8908792 | 679.9715284 | 700.9312038 | -0.085504856 |
| homeostatic | 9dpa | 39.02643727 | 28.31129958 | 33.66886842 | -0.460810633 |
| homeostatic | 9dpa | 48.40436997 | 41.13509037 | 44.76973017 | -0.230613797 |
| homeostatic | 9dpa | 87.80188331 | 69.3369913 | 78.56943731 | -0.344022847 |
| homeostatic | 9dpa | 42.20007567 | 22.31835557 | 32.25921562 | -0.918152038 |
| homeostatic | 9dpa | 63.08948693 | 21.41622063 | 42.25285378 | -1.557348643 |
| homeostatic | 9dpa | 72.87566444 | 82.85814093 | 77.86690269 | 0.181063487 |
| homeostatic | 9dpa | 71.1849305 | 92.61995637 | 81.90244343 | 0.378164032 |
| homeostatic | 9dpa | 57.59149623 | 49.52769817 | 53.5595972 | -0.213531763 |
| homeostatic | 9dpa | 13.33842904 | 25.02561933 | 19.18202419 | 0.908099024 |
| homeostatic | 9dpa | 45.01452322 | 19.88330259 | 32.44891291 | -1.176920595 |
| homeostatic | 9dpa | 93.17332805 | 87.28662016 | 90.2299741 | -0.106136911 |
| homeostatic | 9dpa | 77.21138053 | 41.09278574 | 59.15208314 | -0.910001324 |
| homeostatic | 9dpa | 42.98322697 | 65.06123031 | 54.02222864 | 0.596133098 |
| homeostatic | 9dpa | 35.18921713 | 22.55064237 | 28.86992975 | -0.641262193 |
| homeostatic | 9dpa | 31.92198974 | 25.47409818 | 28.69804396 | -0.324941011 |
| homeostatic | 9dpa | 46.12544374 | 91.41494895 | 68.77019635 | 0.986917995 |
| homeostatic | 9dpa | 58.37841302 | 25.68697196 | 42.03269249 | -1.181989166 |
| homeostatic | 9dpa | 401.9294465 | 381.8266012 | 391.8780239 | -0.071456492 |
| homeostatic | 9dpa | 129.919154 | 155.5316601 | 142.7254071 | 0.259423421 |
| homeostatic | 9dpa | 124.0972577 | 102.9988604 | 113.548059 | -0.273677404 |
| homeostatic | 9dpa | 32.33131309 | 75.32397493 | 53.82764401 | 1.219426635 |
| homeostatic | 9dpa | 40.40115237 | 49.95580724 | 45.1784798 | 0.304778674 |
| homeostatic | 9dpa | 5515.104081 | 5368.855085 | 5441.979583 | -0.038679206 |
| homeostatic | 9dpa | 114.8222418 | 106.2701952 | 110.5462185 | -0.11793334 |
| homeostatic | 9dpa | 493.1116953 | 462.4560408 | 477.783868 | -0.091849328 |
| homeostatic | 9dpa | 34.0181853 | 9.350129126 | 21.68415721 | -1.858943309 |
| homeostatic | 9dpa | 9.613756109 | 34.88479024 | 22.24927318 | 1.859030712 |
| homeostatic | 9dpa | 335.3704607 | 271.2686199 | 303.3195403 | -0.305684929 |
| homeostatic | 9dpa | 66.36348794 | 23.08588655 | 44.72468724 | -1.522052664 |
| homeostatic | 9dpa | 12.62795379 | 45.79785369 | 29.21290374 | 1.857276071 |
| homeostatic | 9dpa | 92.58235892 | 86.36474561 | 89.47355227 | -0.103218256 |
| homeostatic | 9dpa | 98.51929843 | 104.8674921 | 101.6933952 | 0.096040433 |
| homeostatic | 9dpa | 193.6923209 | 183.8654273 | 188.7788741 | -0.064914468 |
| homeostatic | 9dpa | 268.7608506 | 255.9294741 | 262.3451623 | -0.071739816 |
| homeostatic | 9dpa | 11.72595709 | 42.53877794 | 27.13236752 | 1.856725109 |
| homeostatic | 9dpa | 82.95176404 | 167.3992802 | 125.1755221 | 1.012850916 |
| homeostatic | 9dpa | 133.720406 | 117.8195648 | 125.7699854 | -0.184047475 |

| | | | | | |
|---|---|---|---|---|---|
| homeostatic | 9dpa | 1030.069551 | 962.8679263 | 996.4687388 | -0.098627092 |
| homeostatic | 9dpa | 35.38819943 | 68.53749589 | 51.96284766 | 0.952848266 |
| homeostatic | 9dpa | 11.61359803 | 33.10740284 | 22.36050044 | 1.510862283 |
| homeostatic | 9dpa | 167.658464 | 104.4491699 | 136.053817 | -0.683597088 |
| homeostatic | 9dpa | 48.57627041 | 57.0871371 | 52.83170375 | 0.231443535 |
| homeostatic | 9dpa | 88.49548022 | 46.46215501 | 67.47881761 | -0.929223435 |
| homeostatic | 9dpa | 208.8621398 | 258.7090772 | 233.7856085 | 0.308272777 |
| homeostatic | 9dpa | 50.77718084 | 61.71078151 | 56.24398117 | 0.280088125 |
| homeostatic | 9dpa | 19.15573049 | 6.465164202 | 12.81044735 | -1.562904194 |
| homeostatic | 9dpa | 47931.81271 | 42974.39203 | 45453.10237 | -0.157489919 |
| homeostatic | 9dpa | 122.5289864 | 91.4199892 | 106.9744878 | -0.421920531 |
| homeostatic | 9dpa | 166.3060531 | 61.25750769 | 113.7817804 | -1.440539043 |
| homeostatic | 9dpa | 50.41140534 | 46.36765465 | 48.38952999 | -0.115933235 |
| homeostatic | 9dpa | 4551.955596 | 4341.352814 | 4446.654205 | -0.067834773 |
| homeostatic | 9dpa | 28.58233537 | 46.16721843 | 37.3747769 | 0.690689186 |
| homeostatic | 9dpa | 47.41578912 | 30.8588818 | 39.13733546 | -0.623226072 |
| homeostatic | 9dpa | 129.9506644 | 123.5296458 | 126.7401551 | -0.085031274 |
| homeostatic | 9dpa | 95.20571744 | 103.2511399 | 99.2284287 | 0.124868471 |
| homeostatic | 9dpa | 7.794937386 | 22.51758832 | 15.15626285 | 1.529814196 |
| homeostatic | 9dpa | 92.4279574 | 25.63471073 | 59.03133406 | -1.850423612 |
| homeostatic | 9dpa | 13.07895214 | 47.27778277 | 30.17836746 | 1.852613457 |
| homeostatic | 9dpa | 100.3634723 | 42.89422118 | 71.62884674 | -1.226255059 |
| homeostatic | 9dpa | 53.09936775 | 64.62846594 | 58.86391684 | 0.285163687 |
| homeostatic | 9dpa | 11.91051876 | 24.43475804 | 18.1726384 | 1.036119015 |
| homeostatic | 9dpa | 62.25353266 | 54.96225738 | 58.60789502 | -0.18286522 |
| homeostatic | 9dpa | 47.67140951 | 16.37280139 | 32.02210545 | -1.542404712 |
| homeostatic | 9dpa | 46.12201965 | 70.75964507 | 58.44083236 | 0.61514824 |
| homeostatic | 9dpa | 42.61992636 | 32.63117722 | 37.62555179 | -0.389180653 |
| homeostatic | 9dpa | 104.8365856 | 94.23820778 | 99.53739669 | -0.159086413 |
| homeostatic | 9dpa | 107.4243591 | 124.4502453 | 115.9373022 | 0.205351472 |
| homeostatic | 9dpa | 126.5470463 | 138.1119643 | 132.3295053 | 0.133536194 |
| homeostatic | 9dpa | 33.35510339 | 38.58610435 | 35.97060387 | 0.200435405 |
| homeostatic | 9dpa | 123.3906208 | 112.3152877 | 117.8529543 | -0.134786631 |
| homeostatic | 9dpa | 32.21299208 | 59.86226244 | 46.03762726 | 0.89497324 |
| homeostatic | 9dpa | 46.44719934 | 72.33317528 | 59.39018731 | 0.637242073 |
| homeostatic | 9dpa | 727.1131542 | 792.2014708 | 759.6573125 | 0.123078672 |
| homeostatic | 9dpa | 67.08770308 | 42.06451732 | 54.5761102 | -0.672317822 |
| homeostatic | 9dpa | 82.39531372 | 127.8909517 | 105.1431327 | 0.634061091 |
| homeostatic | 9dpa | 42.19702325 | 34.94990505 | 38.57346415 | -0.263349536 |
| homeostatic | 9dpa | 33.38111572 | 24.91454368 | 29.1478297 | -0.422510702 |
| homeostatic | 9dpa | 474.690384 | 444.9590137 | 459.8246989 | -0.090464077 |
| homeostatic | 9dpa | 37.33962351 | 61.69128355 | 49.51545353 | 0.722546282 |
| homeostatic | 9dpa | 68.20269121 | 35.9280877 | 52.06538946 | -0.926296225 |
| homeostatic | 9dpa | 9.855791037 | 20.17713727 | 15.01646416 | 1.03461854 |
| homeostatic | 9dpa | 802.8756542 | 765.3801961 | 784.1279251 | -0.068732522 |

| | | | | | |
|---|---|---|---|---|---|
| homeostatic | 9dpa | 445.2784934 | 428.0928304 | 436.6856619 | -0.058465238 |
| homeostatic | 9dpa | 105.1351861 | 159.5109563 | 132.3230712 | 0.600519718 |
| homeostatic | 9dpa | 62.14928417 | 75.85441658 | 69.00185037 | 0.279108811 |
| homeostatic | 9dpa | 61.91703927 | 69.82526987 | 65.87115457 | 0.179024495 |
| homeostatic | 9dpa | 25.4029672 | 39.64511833 | 32.52404276 | 0.64337279 |
| homeostatic | 9dpa | 14.88294554 | 53.61890541 | 34.25092547 | 1.847909675 |
| homeostatic | 9dpa | 292.9936048 | 233.8857745 | 263.4396897 | -0.325238219 |
| homeostatic | 9dpa | 89.59647874 | 173.3704446 | 131.4834617 | 0.952010167 |
| homeostatic | 9dpa | 399.6294859 | 373.357754 | 386.49362 | -0.096247676 |
| homeostatic | 9dpa | 42.92911375 | 11.9290238 | 27.42906878 | -1.848427464 |
| homeostatic | 9dpa | 51.01472144 | 69.13426319 | 60.07449232 | 0.438133264 |
| homeostatic | 9dpa | 68.95181676 | 55.06398283 | 62.0078998 | -0.312859146 |
| homeostatic | 9dpa | 46.84503297 | 51.8872332 | 49.36613308 | 0.14063412 |
| homeostatic | 9dpa | 191.5551984 | 204.7756843 | 198.1654414 | 0.100767276 |
| homeostatic | 9dpa | 69.97770857 | 80.81822825 | 75.39796841 | 0.208615175 |
| homeostatic | 9dpa | 24.65353668 | 47.15315436 | 35.90334552 | 0.93176981 |
| homeostatic | 9dpa | 24.65353668 | 47.15315436 | 35.90334552 | 0.93176981 |
| homeostatic | 9dpa | 81.99414622 | 54.2104541 | 68.10230016 | -0.595771119 |
| homeostatic | 9dpa | 62.90701052 | 80.58631519 | 71.74666286 | 0.35910436 |
| homeostatic | 9dpa | 50.73136805 | 61.43968205 | 56.08552505 | 0.276009276 |
| homeostatic | 9dpa | 26.23820033 | 21.63762418 | 23.93791225 | -0.267527707 |
| homeostatic | 9dpa | 99.94016031 | 92.23204242 | 96.08610136 | -0.123235891 |
| homeostatic | 9dpa | 102.4887831 | 94.44646563 | 98.46762437 | -0.107680999 |
| homeostatic | 9dpa | 195.9074136 | 219.1222676 | 207.5148406 | 0.165686989 |
| homeostatic | 9dpa | 84.36142502 | 72.95656861 | 78.65899681 | -0.210773954 |
| homeostatic | 9dpa | 434.6865294 | 390.9014099 | 412.7939697 | -0.150548705 |
| homeostatic | 9dpa | 12.07747386 | 26.71186023 | 19.39466704 | 1.147587613 |
| homeostatic | 9dpa | 57.83823465 | 62.5223327 | 60.18028368 | 0.122870199 |
| homeostatic | 9dpa | 206.9154076 | 193.0059018 | 199.9606547 | -0.094306585 |
| homeostatic | 9dpa | 80.85277463 | 28.55128715 | 54.70203089 | -1.499453258 |
| homeostatic | 9dpa | 17.77386585 | 50.13634673 | 33.95510629 | 1.497098106 |
| homeostatic | 9dpa | 55.04345868 | 45.50498718 | 50.27422293 | -0.265271102 |
| homeostatic | 9dpa | 606.1465622 | 577.0919098 | 591.619236 | -0.072770482 |
| homeostatic | 9dpa | 58.54111022 | 52.36229977 | 55.45170499 | -0.149338812 |
| homeostatic | 9dpa | 25.11610153 | 57.86844329 | 41.49227241 | 1.203269401 |
| homeostatic | 9dpa | 29.17902267 | 83.24065955 | 56.20984111 | 1.512982273 |
| homeostatic | 9dpa | 23.87355071 | 31.73443665 | 27.80399368 | 0.408469954 |
| homeostatic | 9dpa | 152.2999611 | 143.8223371 | 148.0611491 | -0.076554431 |
| homeostatic | 9dpa | 104.4841598 | 75.1842316 | 89.8341957 | -0.474665255 |
| homeostatic | 9dpa | 24.05604331 | 29.88082036 | 26.96843183 | 0.312136943 |
| homeostatic | 9dpa | 55.90518019 | 36.46880208 | 46.18699114 | -0.618030085 |
| homeostatic | 9dpa | 81.29570716 | 54.43640626 | 67.86605671 | -0.579870913 |
| homeostatic | 9dpa | 34.92893286 | 28.45749761 | 31.69321523 | -0.300227909 |
| homeostatic | 9dpa | 687.3743918 | 710.8779071 | 699.1261494 | 0.047571159 |
| homeostatic | 9dpa | 7.666971945 | 27.61094184 | 17.63895689 | 1.846296731 |

| | | | | | |
|---|---|---|---|---|---|
| homeostatic | 9dpa | 264.7727277 | 285.335311 | 275.0540194 | 0.110188057 |
| homeostatic | 9dpa | 39.11029292 | 50.14713139 | 44.62871215 | 0.359783251 |
| homeostatic | 9dpa | 106.7204923 | 113.6781955 | 110.1993439 | 0.083555847 |
| homeostatic | 9dpa | 123.1640978 | 151.1337401 | 137.1489189 | 0.292239863 |
| homeostatic | 9dpa | 52.05073107 | 101.5273553 | 76.78904319 | 0.963852685 |
| homeostatic | 9dpa | 27.10117395 | 60.03281048 | 43.56699221 | 1.147689086 |
| homeostatic | 9dpa | 71.39239621 | 87.48812099 | 79.4402586 | 0.294779669 |
| homeostatic | 9dpa | 560.5872925 | 637.8455134 | 599.216403 | 0.185500989 |
| homeostatic | 9dpa | 148.8610055 | 116.9785042 | 132.9197549 | -0.344184253 |
| homeostatic | 9dpa | 32.9338984 | 26.4684214 | 29.7011599 | -0.306096298 |
| homeostatic | 9dpa | 76.19457462 | 70.33850507 | 73.26653985 | -0.122939706 |
| homeostatic | 9dpa | 76.7595724 | 63.10406634 | 69.93181937 | -0.28535202 |
| homeostatic | 9dpa | 49.13009936 | 13.69126051 | 31.41067994 | -1.840489403 |
| homeostatic | 9dpa | 68.34560225 | 24.14225844 | 46.24393034 | -1.503478711 |
| homeostatic | 9dpa | 6569.7075 | 6875.022898 | 6722.365199 | 0.065919653 |
| homeostatic | 9dpa | 118.6601432 | 134.3567224 | 126.5084328 | 0.181422037 |
| homeostatic | 9dpa | 71.30470837 | 61.76911074 | 66.53690955 | -0.201144357 |
| homeostatic | 9dpa | 16.13372543 | 29.484866 | 22.80929572 | 0.866325442 |
| homeostatic | 9dpa | 171.6868092 | 140.8604619 | 156.2736355 | -0.287418964 |
| homeostatic | 9dpa | 136.5538065 | 108.3981599 | 122.4759832 | -0.330322541 |
| homeostatic | 9dpa | 238.8884891 | 207.6094612 | 223.2489751 | -0.20203812 |
| homeostatic | 9dpa | 2005.832461 | 2182.91511 | 2094.373786 | 0.121308291 |
| homeostatic | 9dpa | 31.37452613 | 57.17480632 | 44.27466623 | 0.866282621 |
| homeostatic | 9dpa | 256.4925454 | 227.6520118 | 242.0722786 | -0.172473758 |
| homeostatic | 9dpa | 5081.867957 | 5286.236643 | 5184.0523 | 0.057321139 |
| homeostatic | 9dpa | 646.4791515 | 716.6413834 | 681.5602674 | 0.149835945 |
| homeostatic | 9dpa | 28.71895236 | 23.64593953 | 26.18244594 | -0.299384791 |
| homeostatic | 9dpa | 15.58242723 | 36.32928585 | 25.95585654 | 1.218700871 |
| homeostatic | 9dpa | 18.18818723 | 40.68084032 | 29.43451378 | 1.161033412 |
| homeostatic | 9dpa | 14.23309434 | 32.32151033 | 23.27730234 | 1.18249093 |
| homeostatic | 9dpa | 22.5396685 | 35.53513942 | 29.03740396 | 0.652949485 |
| homeostatic | 9dpa | 59.5739152 | 31.27092372 | 45.42241946 | -0.92967196 |
| homeostatic | 9dpa | 198.0963728 | 243.9472655 | 221.0218191 | 0.298678575 |
| homeostatic | 9dpa | 21.32913812 | 32.62872805 | 26.97893309 | 0.613887229 |
| homeostatic | 9dpa | 66.63351155 | 51.01372208 | 58.82361682 | -0.383056127 |
| homeostatic | 9dpa | 40.12606138 | 26.38712078 | 33.25659108 | -0.61046517 |
| homeostatic | 9dpa | 203.2152956 | 249.1694419 | 226.1923687 | 0.291516712 |
| homeostatic | 9dpa | 204.3330322 | 237.0844367 | 220.7087344 | 0.213467553 |
| homeostatic | 9dpa | 79.19226982 | 91.25958261 | 85.22592622 | 0.208538426 |
| homeostatic | 9dpa | 8.568968645 | 30.71845769 | 19.64371317 | 1.839882281 |
| homeostatic | 9dpa | 4499.23503 | 3986.003984 | 4242.619507 | -0.174750593 |
| homeostatic | 9dpa | 63.56404575 | 57.18146403 | 60.37275489 | -0.147859555 |
| homeostatic | 9dpa | 50.77283388 | 64.67445197 | 57.72364293 | 0.347232395 |
| homeostatic | 9dpa | 64.47519105 | 104.031909 | 84.25355005 | 0.689938088 |
| homeostatic | 9dpa | 29.03348361 | 43.44005961 | 36.23677161 | 0.58236057 |

| | | | | | |
|---|---|---|---|---|---|
| homeostatic | 9dpa | 308.5172877 | 326.5670809 | 317.5421843 | 0.085112577 |
| homeostatic | 9dpa | 16.66613983 | 31.66185558 | 24.16399771 | 0.920430465 |
| homeostatic | 9dpa | 1203.000503 | 1259.468027 | 1231.234265 | 0.065381877 |
| homeostatic | 9dpa | 84.96991148 | 74.83263693 | 79.9012742 | -0.193511598 |
| homeostatic | 9dpa | 2250.872417 | 2347.685876 | 2299.279146 | 0.060194451 |
| homeostatic | 9dpa | 31.80975348 | 59.1990109 | 45.50438219 | 0.894190187 |
| homeostatic | 9dpa | 95.59673203 | 62.27739957 | 78.9370658 | -0.617878916 |
| homeostatic | 9dpa | 91.22756414 | 40.69559521 | 65.96157967 | -1.16346557 |
| homeostatic | 9dpa | 7.789983744 | 27.85603146 | 17.8230076 | 1.839397004 |
| homeostatic | 9dpa | 927.7689874 | 865.2920123 | 896.5304998 | -0.10069893 |
| homeostatic | 9dpa | 508.3982113 | 487.9429144 | 498.1705628 | -0.060893269 |
| homeostatic | 9dpa | 3936.919604 | 3785.588011 | 3861.253807 | -0.055813093 |
| homeostatic | 9dpa | 49.54926431 | 44.29042741 | 46.91984586 | -0.153892649 |
| homeostatic | 9dpa | 56.98739105 | 39.60491628 | 48.29615367 | -0.530913884 |
| homeostatic | 9dpa | 28.31472542 | 44.47595005 | 36.39533773 | 0.648041787 |
| homeostatic | 9dpa | 18.05575073 | 5.008997746 | 11.53237424 | -1.841014101 |
| homeostatic | 9dpa | 38.98394877 | 25.42336101 | 32.20365489 | -0.619847244 |
| homeostatic | 9dpa | 70.38591046 | 57.64879628 | 64.01735337 | -0.278479356 |
| homeostatic | 9dpa | 1165.478945 | 1113.25838 | 1139.368663 | -0.066642515 |
| homeostatic | 9dpa | 30.09239458 | 25.55409602 | 27.8232453 | -0.243404246 |
| homeostatic | 9dpa | 70.11610969 | 59.41614417 | 64.76612693 | -0.241714548 |
| homeostatic | 9dpa | 37.3698082 | 24.30501278 | 30.83741049 | -0.625016092 |
| homeostatic | 9dpa | 501.0759912 | 531.3611698 | 516.2185805 | 0.08215787 |
| homeostatic | 9dpa | 44.47343039 | 59.08812733 | 51.78077886 | 0.41736741 |
| homeostatic | 9dpa | 184.2222697 | 210.3180162 | 197.2701429 | 0.19275584 |
| homeostatic | 9dpa | 57.84436928 | 52.1158324 | 54.98010084 | -0.142600323 |
| homeostatic | 9dpa | 54.64784996 | 19.60804026 | 37.12794511 | -1.478639259 |
| homeostatic | 9dpa | 33.34364128 | 41.59066091 | 37.4671511 | 0.327218531 |
| homeostatic | 9dpa | 411.7434231 | 135.712574 | 273.7279986 | -1.600999563 |
| homeostatic | 9dpa | 122.064151 | 92.74979228 | 107.4069716 | -0.396004082 |
| homeostatic | 9dpa | 72.84385389 | 110.527304 | 91.68557896 | 0.60167464 |
| homeostatic | 9dpa | 47.02697874 | 113.693217 | 80.36009789 | 1.273742806 |
| homeostatic | 9dpa | 31.59194571 | 17.35764235 | 24.47479403 | -0.866141006 |
| homeostatic | 9dpa | 19.5802888 | 5.500767745 | 12.54052827 | -1.838177612 |
| homeostatic | 9dpa | 8.834262371 | 25.93536839 | 17.38481538 | 1.553414805 |
| homeostatic | 9dpa | 34.51161068 | 78.55356672 | 56.5325887 | 1.185597784 |
| homeostatic | 9dpa | 91.26329213 | 85.32487516 | 88.29408365 | -0.091940125 |
| homeostatic | 9dpa | 67.25795969 | 60.40810865 | 63.83303417 | -0.172333176 |
| homeostatic | 9dpa | 2540.689656 | 2354.49733 | 2447.593493 | -0.108977318 |
| homeostatic | 9dpa | 30.74209206 | 8.629506581 | 19.68579932 | -1.833557556 |
| homeostatic | 9dpa | 376.9794983 | 390.7114557 | 383.845477 | 0.05456786 |
| homeostatic | 9dpa | 28.65069879 | 24.65127587 | 26.65098733 | -0.21503557 |
| homeostatic | 9dpa | 7403.74127 | 7054.389405 | 7229.065337 | -0.069648251 |
| homeostatic | 9dpa | 342.9020357 | 381.5677348 | 362.2348852 | 0.157299591 |
| homeostatic | 9dpa | 106.3492358 | 86.56887241 | 96.45905413 | -0.295751548 |

| | | | | | |
|---|---|---|---|---|---|
| homeostatic | 9dpa | 41.58266986 | 22.01775144 | 31.80021065 | -0.918848465 |
| homeostatic | 9dpa | 288.0151351 | 242.9855258 | 265.5003304 | -0.24687189 |
| homeostatic | 9dpa | 88.49613762 | 31.4201127 | 59.95812516 | -1.493728791 |
| homeostatic | 9dpa | 40.99859364 | 33.25963013 | 37.12911189 | -0.302639928 |
| homeostatic | 9dpa | 60.15698522 | 68.18793759 | 64.17246141 | 0.182912099 |
| homeostatic | 9dpa | 179.0408649 | 188.4538006 | 183.7473328 | 0.083029739 |
| homeostatic | 9dpa | 7.210692501 | 25.67403039 | 16.44236144 | 1.833847409 |
| homeostatic | 9dpa | 178.2323355 | 160.863165 | 169.5477503 | -0.142286936 |
| homeostatic | 9dpa | 166.033254 | 188.8798558 | 177.4565549 | 0.187779058 |
| homeostatic | 9dpa | 75.641712 | 92.36513066 | 84.00342133 | 0.286776351 |
| homeostatic | 9dpa | 88.38519719 | 106.7781106 | 97.58165391 | 0.273300156 |
| homeostatic | 9dpa | 35.29536184 | 27.60610155 | 31.4507317 | -0.341098223 |
| homeostatic | 9dpa | 91.77659134 | 60.55132578 | 76.16395856 | -0.598567833 |
| homeostatic | 9dpa | 40.98491651 | 14.46711397 | 27.72601524 | -1.503410989 |
| homeostatic | 9dpa | 1304.072358 | 1239.368956 | 1271.720657 | -0.075000951 |
| homeostatic | 9dpa | 84.32661755 | 37.61649071 | 60.97155413 | -1.164445157 |
| homeostatic | 9dpa | 539.6081766 | 444.8542391 | 492.2312079 | -0.279956458 |
| homeostatic | 9dpa | 183.8199215 | 156.9682835 | 170.3941025 | -0.22394679 |
| homeostatic | 9dpa | 183.2990551 | 231.7440854 | 207.5215703 | 0.336282334 |
| homeostatic | 9dpa | 812.6950547 | 888.0807968 | 850.3879258 | 0.129431992 |
| homeostatic | 9dpa | 34.90407301 | 44.67392584 | 39.78899942 | 0.355717558 |
| homeostatic | 9dpa | 50.30567669 | 14.17448693 | 32.24008181 | -1.827047151 |
| homeostatic | 9dpa | 124.1114424 | 114.3291127 | 119.2202776 | -0.106796203 |
| homeostatic | 9dpa | 12300.66757 | 14522.32435 | 13411.49596 | 0.239526793 |
| homeostatic | 9dpa | 120.2502346 | 111.5477976 | 115.8990161 | -0.098965746 |
| homeostatic | 9dpa | 23.69600105 | 32.57043788 | 28.13321946 | 0.466644956 |
| homeostatic | 9dpa | 14.45392199 | 32.53831095 | 23.49611647 | 1.171385847 |
| homeostatic | 9dpa | 138.5408433 | 101.7874815 | 120.1641624 | -0.445023919 |
| homeostatic | 9dpa | 32.15519955 | 25.67209445 | 28.913647 | -0.311155855 |
| homeostatic | 9dpa | 32.8704589 | 14.83235002 | 23.85140446 | -1.148290631 |
| homeostatic | 9dpa | 227.6472905 | 204.2225602 | 215.9349254 | -0.153879909 |
| homeostatic | 9dpa | 234.7280933 | 197.4625435 | 216.0953184 | -0.251852595 |
| homeostatic | 9dpa | 79.30381885 | 66.46182549 | 72.88282217 | -0.263948401 |
| homeostatic | 9dpa | 22.56484301 | 28.14473557 | 25.35478929 | 0.301915878 |
| homeostatic | 9dpa | 133.4160803 | 83.22409408 | 108.3200872 | -0.679794011 |
| homeostatic | 9dpa | 379.9758852 | 398.3500035 | 389.1629443 | 0.062178106 |
| homeostatic | 9dpa | 787.8498135 | 856.8027885 | 822.326301 | 0.121191407 |
| homeostatic | 9dpa | 105.2383044 | 117.9589682 | 111.5986363 | 0.16987887 |
| homeostatic | 9dpa | 77.92164001 | 100.5449357 | 89.23328787 | 0.363852143 |
| homeostatic | 9dpa | 326.494059 | 305.807263 | 316.150661 | -0.097436495 |
| homeostatic | 9dpa | 10.82396039 | 38.43157239 | 24.62776639 | 1.825838316 |
| homeostatic | 9dpa | 433.563821 | 496.8477552 | 465.2057881 | 0.195450047 |
| homeostatic | 9dpa | 433.563821 | 496.8477552 | 465.2057881 | 0.195450047 |
| homeostatic | 9dpa | 37.42622693 | 31.529502 | 34.47786446 | -0.230751224 |
| homeostatic | 9dpa | 164.6773603 | 106.5336218 | 135.605491 | -0.627269182 |

| | | | | | |
|---|---|---|---|---|---|
| homeostatic | 9dpa | 9.75833896 | 22.24655846 | 16.00244871 | 1.189175163 |
| homeostatic | 9dpa | 42.93251547 | 67.37116998 | 55.15184272 | 0.651637439 |
| homeostatic | 9dpa | 34.0474249 | 27.94307729 | 30.99525109 | -0.287725856 |
| homeostatic | 9dpa | 324.3941076 | 342.8267619 | 333.6104348 | 0.079814554 |
| homeostatic | 9dpa | 302.4787701 | 353.9315847 | 328.2051774 | 0.227655584 |
| homeostatic | 9dpa | 45.98057748 | 42.17953886 | 44.08005817 | -0.133693799 |
| homeostatic | 9dpa | 40.28814176 | 50.17869477 | 45.23341827 | 0.321033709 |
| homeostatic | 9dpa | 192.1716431 | 175.7424264 | 183.9570348 | -0.132261307 |
| homeostatic | 9dpa | 74.28843774 | 136.3258248 | 105.3071313 | 0.875831684 |
| homeostatic | 9dpa | 132.5200942 | 120.7079417 | 126.614018 | -0.131984102 |
| homeostatic | 9dpa | 149.4880727 | 182.9289491 | 166.2085109 | 0.291298369 |
| homeostatic | 9dpa | 59.81022907 | 51.07350689 | 55.44186798 | -0.231950467 |
| homeostatic | 9dpa | 111.6773606 | 91.12139699 | 101.3993788 | -0.297535563 |
| homeostatic | 9dpa | 59.32037419 | 72.42979292 | 65.87508355 | 0.290704953 |
| homeostatic | 9dpa | 59.32037419 | 72.42979292 | 65.87508355 | 0.290704953 |
| homeostatic | 9dpa | 59.32037419 | 72.42979292 | 65.87508355 | 0.290704953 |
| homeostatic | 9dpa | 119.4899946 | 142.0205455 | 130.7552701 | 0.249389977 |
| homeostatic | 9dpa | 624.9381402 | 654.6588795 | 639.7985099 | 0.070918136 |
| homeostatic | 9dpa | 30.97026375 | 39.12135137 | 35.04580756 | 0.329696214 |
| homeostatic | 9dpa | 29.95114586 | 56.78902287 | 43.37008436 | 0.921739369 |
| homeostatic | 9dpa | 6129.038038 | 5859.635543 | 5994.33679 | -0.064871746 |
| homeostatic | 9dpa | 102.3535817 | 110.4573391 | 106.4054604 | 0.109513757 |
| homeostatic | 9dpa | 57.96487099 | 53.88445212 | 55.92466155 | -0.110048484 |
| homeostatic | 9dpa | 37.02876321 | 84.84634988 | 60.93755654 | 1.195671367 |
| homeostatic | 9dpa | 24.71553193 | 35.14103526 | 29.9282836 | 0.502255051 |
| homeostatic | 9dpa | 39.78280848 | 48.70018496 | 44.24149672 | 0.297195129 |
| homeostatic | 9dpa | 76.17089488 | 83.89253636 | 80.03171562 | 0.141193123 |
| homeostatic | 9dpa | 88.84091282 | 82.87490602 | 85.85790942 | -0.09895049 |
| homeostatic | 9dpa | 35.90123553 | 47.30176318 | 41.60149936 | 0.403113583 |
| homeostatic | 9dpa | 26.16409708 | 20.05973775 | 23.11191742 | -0.396727196 |
| homeostatic | 9dpa | 294.1254548 | 279.5442393 | 286.8348471 | -0.075708293 |
| homeostatic | 9dpa | 33.46354348 | 26.03924084 | 29.75139216 | -0.363720484 |
| homeostatic | 9dpa | 101.3297953 | 123.1057949 | 112.2177951 | 0.277109994 |
| homeostatic | 9dpa | 11.95145627 | 42.25796397 | 27.10471012 | 1.820594743 |
| homeostatic | 9dpa | 28.37524732 | 23.15496507 | 25.7651062 | -0.307704719 |
| homeostatic | 9dpa | 145.639484 | 182.034229 | 163.8368565 | 0.320790635 |
| homeostatic | 9dpa | 478.7550432 | 423.5046688 | 451.129856 | -0.178434211 |
| homeostatic | 9dpa | 35.15809042 | 98.97047446 | 67.06428244 | 1.493246537 |
| homeostatic | 9dpa | 59.7869032 | 26.88162124 | 43.33426222 | -1.149308327 |
| homeostatic | 9dpa | 82.79249605 | 89.90449459 | 86.34849532 | 0.114675318 |
| homeostatic | 9dpa | 258.6582116 | 245.9010941 | 252.2796528 | -0.070567159 |
| homeostatic | 9dpa | 298.5278174 | 280.26717 | 289.3974937 | -0.084218593 |
| homeostatic | 9dpa | 182.9088487 | 169.0278884 | 175.9683685 | -0.121235739 |
| homeostatic | 9dpa | 27.49494442 | 12.39583733 | 19.94539088 | -1.14366582 |
| homeostatic | 9dpa | 58.31258906 | 48.78137779 | 53.54698343 | -0.25424108 |

| | | | | | |
|---|---|---|---|---|---|
| homeostatic | 9dpa | 37.31908356 | 29.11078706 | 33.21493531 | -0.368078269 |
| homeostatic | 9dpa | 36.48248999 | 12.90395031 | 24.69322015 | -1.499526527 |
| homeostatic | 9dpa | 1330.12548 | 1417.731537 | 1373.928508 | 0.092074474 |
| homeostatic | 9dpa | 36.56433274 | 39.75446098 | 38.15939686 | 0.133592115 |
| homeostatic | 9dpa | 106.0433754 | 92.15163789 | 99.09750665 | -0.197135375 |
| homeostatic | 9dpa | 16.22577802 | 24.98120574 | 20.60349188 | 0.618684232 |
| homeostatic | 9dpa | 16.16310386 | 36.95563902 | 26.55937144 | 1.191579171 |
| homeostatic | 9dpa | 107.2156147 | 100.0942234 | 103.6549191 | -0.09771438 |
| homeostatic | 9dpa | 158.4345002 | 138.986897 | 148.7106986 | -0.188810147 |
| homeostatic | 9dpa | 12.29477698 | 22.69193703 | 17.49335701 | 0.876911991 |
| homeostatic | 9dpa | 806.386066 | 724.7358404 | 765.5609532 | -0.154985815 |
| homeostatic | 9dpa | 574.8686536 | 621.8315854 | 598.3501195 | 0.111080097 |
| homeostatic | 9dpa | 119.9781779 | 136.6615731 | 128.3198755 | 0.18853764 |
| homeostatic | 9dpa | 48.9523888 | 42.63355327 | 45.79297104 | -0.203619772 |
| homeostatic | 9dpa | 88.74183798 | 66.92006955 | 77.83095377 | -0.413157151 |
| homeostatic | 9dpa | 128.2562313 | 99.7546963 | 114.0054638 | -0.365689261 |
| homeostatic | 9dpa | 37.07327791 | 31.0262582 | 34.04976806 | -0.26491011 |
| homeostatic | 9dpa | 10.54030952 | 19.99673669 | 15.2685231 | 0.927300635 |
| homeostatic | 9dpa | 34.25247584 | 97.68484814 | 65.96866199 | 1.511677479 |
| homeostatic | 9dpa | 130.0127585 | 110.553563 | 120.2831608 | -0.229968906 |
| homeostatic | 9dpa | 82.32736637 | 65.22255202 | 73.77495919 | -0.339677763 |
| homeostatic | 9dpa | 133.9585706 | 118.7316821 | 126.3451263 | -0.174277849 |
| homeostatic | 9dpa | 239.7173418 | 276.4837592 | 258.1005505 | 0.206899499 |
| homeostatic | 9dpa | 68.38270291 | 57.11041263 | 62.74655777 | -0.256435267 |
| homeostatic | 9dpa | 14.72310377 | 22.62307169 | 18.67308773 | 0.618389852 |
| homeostatic | 9dpa | 222.6068954 | 244.4501546 | 233.528525 | 0.130931492 |
| homeostatic | 9dpa | 56.55931329 | 42.75482372 | 49.65706851 | -0.402561275 |
| homeostatic | 9dpa | 2130.082673 | 2068.884847 | 2099.48376 | -0.041028917 |
| homeostatic | 9dpa | 49.8106495 | 71.35309687 | 60.58187318 | 0.515681676 |
| homeostatic | 9dpa | 122.5201552 | 111.4928407 | 117.0064979 | -0.138389593 |
| homeostatic | 9dpa | 39.06274456 | 17.71239017 | 28.38756737 | -1.138547781 |
| homeostatic | 9dpa | 78.8803797 | 35.12204977 | 57.00121474 | -1.168699567 |
| homeostatic | 9dpa | 32.42236131 | 58.64036961 | 45.53136546 | 0.855154806 |
| homeostatic | 9dpa | 41.86264138 | 63.98904151 | 52.92584144 | 0.612782957 |
| homeostatic | 9dpa | 37.79420849 | 13.52429391 | 25.6592512 | -1.477693138 |
| homeostatic | 9dpa | 50.5338764 | 22.78185225 | 36.65786432 | -1.14806535 |
| homeostatic | 9dpa | 392.6553637 | 351.4553107 | 372.0553372 | -0.160777661 |
| homeostatic | 9dpa | 392.6553637 | 351.4553107 | 372.0553372 | -0.160777661 |
| homeostatic | 9dpa | 7.89247112 | 27.86221277 | 17.87734195 | 1.81786237 |
| homeostatic | 9dpa | 67.4465961 | 74.65105577 | 71.04882593 | 0.1413775 |
| homeostatic | 9dpa | 31.19332437 | 69.50979086 | 50.35155762 | 1.156641831 |
| homeostatic | 9dpa | 10.40054839 | 18.90970305 | 14.65512572 | 0.865735688 |
| homeostatic | 9dpa | 336.9235861 | 379.276801 | 358.1001935 | 0.169511006 |
| homeostatic | 9dpa | 66.83366306 | 78.00303623 | 72.41834965 | 0.218272616 |
| homeostatic | 9dpa | 159.118964 | 214.7139185 | 186.9164413 | 0.430580176 |

| | | | | | |
|---|---|---|---|---|---|
| homeostatic | 9dpa | 74.24575942 | 93.8802629 | 84.06301116 | 0.338845391 |
| homeostatic | 9dpa | 24.5980021 | 40.14456577 | 32.37128393 | 0.706526514 |
| homeostatic | 9dpa | 2239.527731 | 1953.023627 | 2096.275679 | -0.197288537 |
| homeostatic | 9dpa | 134.0578274 | 110.5670989 | 122.3124631 | -0.279370128 |
| homeostatic | 9dpa | 92.83319298 | 147.3158472 | 120.0745201 | 0.665887699 |
| homeostatic | 9dpa | 9.737479679 | 34.21619959 | 21.97683964 | 1.81453888 |
| homeostatic | 9dpa | 58.69205794 | 39.30548577 | 48.99877186 | -0.575776975 |
| homeostatic | 9dpa | 15.61509928 | 43.31913335 | 29.46711632 | 1.47226259 |
| homeostatic | 9dpa | 2726.871289 | 2862.0145 | 2794.442894 | 0.069112312 |
| homeostatic | 9dpa | 30.81102366 | 23.93199587 | 27.37150977 | -0.374828031 |
| homeostatic | 9dpa | 135.7114029 | 118.5974159 | 127.1544094 | -0.202106752 |
| homeostatic | 9dpa | 71.7472445 | 95.91445406 | 83.83084928 | 0.415276776 |
| homeostatic | 9dpa | 57.38601416 | 51.25041534 | 54.31821475 | -0.16127327 |
| homeostatic | 9dpa | 771.5429996 | 881.1538799 | 826.3484398 | 0.191417742 |
| homeostatic | 9dpa | 546.9726318 | 584.9836248 | 565.9781283 | 0.099408622 |
| homeostatic | 9dpa | 32.20730016 | 40.5539005 | 36.38060033 | 0.335476126 |
| homeostatic | 9dpa | 30.06367583 | 19.08137983 | 24.57252783 | -0.663089128 |
| homeostatic | 9dpa | 1291.277102 | 1167.139178 | 1229.20814 | -0.144743337 |
| homeostatic | 9dpa | 7760.721369 | 8448.419691 | 8104.57053 | 0.122581222 |
| homeostatic | 9dpa | 10.29390709 | 36.140657 | 23.21728205 | 1.812537707 |
| homeostatic | 9dpa | 84.04623881 | 44.43549874 | 64.24086877 | -0.917739106 |
| homeostatic | 9dpa | 525.8360926 | 590.0110612 | 557.9235769 | 0.165620671 |
| homeostatic | 9dpa | 315.3677878 | 353.6337126 | 334.5007502 | 0.16556388 |
| homeostatic | 9dpa | 349.3844064 | 369.0015415 | 359.1929739 | 0.074248311 |
| homeostatic | 9dpa | 26.15171137 | 38.75927684 | 32.45549411 | 0.567424731 |
| homeostatic | 9dpa | 34.77838282 | 12.44615017 | 23.61226649 | -1.479470531 |
| homeostatic | 9dpa | 534.6554903 | 711.8866216 | 623.271056 | 0.413022039 |
| homeostatic | 9dpa | 165.3649907 | 156.9480861 | 161.1565384 | -0.073553158 |
| homeostatic | 9dpa | 18.02673125 | 50.00404587 | 34.01538856 | 1.473080129 |
| homeostatic | 9dpa | 39.66537456 | 28.17557797 | 33.92047627 | -0.496345507 |
| homeostatic | 9dpa | 68.19916374 | 55.68594807 | 61.94255591 | -0.287048004 |
| homeostatic | 9dpa | 40.05459779 | 49.73050606 | 44.89255192 | 0.311963043 |
| homeostatic | 9dpa | 121.3357899 | 112.8147927 | 117.0752913 | -0.101287841 |
| homeostatic | 9dpa | 198.4709651 | 213.9392589 | 206.205112 | 0.107631029 |
| homeostatic | 9dpa | 352.2259902 | 311.5892281 | 331.9076092 | -0.17870987 |
| homeostatic | 9dpa | 24.9006579 | 7.087243467 | 15.99395068 | -1.812794902 |
| homeostatic | 9dpa | 63.56124719 | 22.44293764 | 43.00209242 | -1.501627233 |
| homeostatic | 9dpa | 95.67652526 | 52.16473095 | 73.92062811 | -0.873693087 |
| homeostatic | 9dpa | 2295.440565 | 2463.211094 | 2379.325829 | 0.10224942 |
| homeostatic | 9dpa | 72.48541678 | 31.93301829 | 52.20921753 | -1.184312541 |
| homeostatic | 9dpa | 37.33611035 | 10.65997872 | 23.99804453 | -1.809332163 |
| homeostatic | 9dpa | 54.17989134 | 29.77478927 | 41.9773403 | -0.862071044 |
| homeostatic | 9dpa | 24.19148438 | 30.36910293 | 27.28029366 | 0.339721531 |
| homeostatic | 9dpa | 97.82709578 | 112.5959962 | 105.211546 | 0.204637936 |
| homeostatic | 9dpa | 45.00083438 | 24.32197915 | 34.66140677 | -0.889306155 |

| | | | | | |
|---|---|---|---|---|---|
| homeostatic | 9dpa | 40.2752059 | 32.49985401 | 36.38752995 | -0.303712698 |
| homeostatic | 9dpa | 42.0768763 | 32.98471564 | 37.53079597 | -0.343228269 |
| homeostatic | 9dpa | 60.9541204 | 21.62159762 | 41.28785901 | -1.496572213 |
| homeostatic | 9dpa | 65.46063566 | 88.0374848 | 76.74906023 | 0.422262863 |
| homeostatic | 9dpa | 49.78536088 | 80.67065513 | 65.22800801 | 0.697241558 |
| homeostatic | 9dpa | 42.03472044 | 22.40362233 | 32.21917139 | -0.908259648 |
| homeostatic | 9dpa | 119.8236215 | 97.09789628 | 108.4607589 | -0.303358553 |
| homeostatic | 9dpa | 243.1180656 | 283.5021687 | 263.3101172 | 0.221068888 |
| homeostatic | 9dpa | 387.8693436 | 359.1026423 | 373.4859929 | -0.10779207 |
| homeostatic | 9dpa | 126.8442368 | 108.7171188 | 117.7806778 | -0.221714531 |
| homeostatic | 9dpa | 58.01011984 | 109.5010769 | 83.75559839 | 0.916214427 |
| homeostatic | 9dpa | 59.94021082 | 21.7056569 | 40.82293386 | -1.462514069 |
| homeostatic | 9dpa | 29.97730202 | 13.25340763 | 21.61535482 | -1.182997677 |
| homeostatic | 9dpa | 122.4786822 | 107.4948271 | 114.9867547 | -0.188668907 |
| homeostatic | 9dpa | 34.18089056 | 18.63141527 | 26.40615291 | -0.87438958 |
| homeostatic | 9dpa | 21.46646641 | 9.515059765 | 15.49076309 | -1.180653806 |
| homeostatic | 9dpa | 59.3835235 | 53.52061523 | 56.45206937 | -0.158597395 |
| homeostatic | 9dpa | 27.43501625 | 9.47354445 | 18.45428035 | -1.539197884 |
| homeostatic | 9dpa | 27.43501625 | 9.47354445 | 18.45428035 | -1.539197884 |
| homeostatic | 9dpa | 27.43501625 | 9.47354445 | 18.45428035 | -1.539197884 |
| homeostatic | 9dpa | 272.6995435 | 245.9852858 | 259.3424147 | -0.153902986 |
| homeostatic | 9dpa | 55.71286883 | 30.77642518 | 43.24464701 | -0.856605191 |
| homeostatic | 9dpa | 38.07658496 | 10.85282845 | 24.46470671 | -1.806692024 |
| homeostatic | 9dpa | 86.77674289 | 45.53224473 | 66.15449381 | -0.929968701 |
| homeostatic | 9dpa | 101.8556334 | 111.3438807 | 106.5997571 | 0.123187996 |
| homeostatic | 9dpa | 44.32759285 | 38.42960457 | 41.37859871 | -0.206295891 |
| homeostatic | 9dpa | 144.1657257 | 76.30830552 | 110.2370156 | -0.917077149 |
| homeostatic | 9dpa | 25.90784157 | 30.47764397 | 28.19274277 | 0.25244249 |
| homeostatic | 9dpa | 657.7857739 | 723.1858835 | 690.4858287 | 0.136721276 |
| homeostatic | 9dpa | 59.9061487 | 51.73998699 | 55.82306784 | -0.209769572 |
| homeostatic | 9dpa | 31.42159391 | 11.35372822 | 21.38766107 | -1.463090239 |
| homeostatic | 9dpa | 73.49426083 | 113.9433291 | 93.71879496 | 0.632394828 |
| homeostatic | 9dpa | 153.2754995 | 140.6345673 | 146.9550334 | -0.124843813 |
| homeostatic | 9dpa | 580.7763344 | 596.012046 | 588.3941902 | 0.040170196 |
| homeostatic | 9dpa | 52.06302559 | 46.5871136 | 49.3250696 | -0.175295739 |
| homeostatic | 9dpa | 104.4992182 | 119.342309 | 111.9207636 | 0.185226535 |
| homeostatic | 9dpa | 3296.21158 | 3173.51399 | 3234.862785 | -0.054969053 |
| homeostatic | 9dpa | 62.11374003 | 34.16124964 | 48.13749484 | -0.863495753 |
| homeostatic | 9dpa | 59.27625644 | 69.66763181 | 64.47194413 | 0.233738797 |
| homeostatic | 9dpa | 88.6681595 | 111.4239105 | 100.046035 | 0.328415297 |
| homeostatic | 9dpa | 38.04034788 | 71.4754167 | 54.75788229 | 0.90858154 |
| homeostatic | 9dpa | 147.215509 | 130.3454633 | 138.7804861 | -0.181976655 |
| homeostatic | 9dpa | 475.6606459 | 525.9848802 | 500.8227631 | 0.147106818 |
| homeostatic | 9dpa | 168.8630397 | 153.518129 | 161.1905844 | -0.129682503 |
| homeostatic | 9dpa | 343.2405794 | 389.6742913 | 366.4574354 | 0.184468942 |

| | | | | | |
|---|---|---|---|---|---|
| homeostatic | 9dpa | 24.64412986 | 16.18033486 | 20.41223236 | -0.613146703 |
| homeostatic | 9dpa | 24.84144496 | 13.84249845 | 19.3419717 | -0.842775898 |
| homeostatic | 9dpa | 1658.031791 | 1499.859626 | 1578.945709 | -0.143890107 |
| homeostatic | 9dpa | 28.9012913 | 15.80145777 | 22.35137453 | -0.861775374 |
| homeostatic | 9dpa | 7.441472771 | 21.26109978 | 14.35128627 | 1.50962239 |
| homeostatic | 9dpa | 52.99523718 | 70.22591512 | 61.61057615 | 0.408460251 |
| homeostatic | 9dpa | 119.9501048 | 91.73724858 | 105.8436767 | -0.386214033 |
| homeostatic | 9dpa | 30.80289767 | 56.55952904 | 43.68121336 | 0.875584942 |
| homeostatic | 9dpa | 85.92279879 | 38.22240789 | 62.07260334 | -1.166398661 |
| homeostatic | 9dpa | 23.2345108 | 18.46524846 | 20.84987963 | -0.325174877 |
| homeostatic | 9dpa | 28.90623623 | 26.08150374 | 27.49386999 | -0.167699723 |
| homeostatic | 9dpa | 122.7462358 | 64.97237412 | 93.85930498 | -0.917928077 |
| homeostatic | 9dpa | 237.1555178 | 253.2426954 | 245.1991066 | 0.09625001 |
| homeostatic | 9dpa | 72.45496757 | 112.0996758 | 92.27732167 | 0.628972903 |
| homeostatic | 9dpa | 178.3253347 | 148.4074286 | 163.3663817 | -0.268447459 |
| homeostatic | 9dpa | 22.28361975 | 6.344730478 | 14.31417511 | -1.805558684 |
| homeostatic | 9dpa | 113.6286348 | 101.6822034 | 107.6554191 | -0.152899493 |
| homeostatic | 9dpa | 59.24166127 | 26.54768805 | 42.89467466 | -1.154094018 |
| homeostatic | 9dpa | 10.39324985 | 36.23726165 | 23.31525575 | 1.802048567 |
| homeostatic | 9dpa | 12.13326053 | 33.56176975 | 22.84751514 | 1.467296852 |
| homeostatic | 9dpa | 27.92024841 | 15.13527911 | 21.52776376 | -0.883274925 |
| homeostatic | 9dpa | 27.64701926 | 12.28455534 | 19.9657873 | -1.17048372 |
| homeostatic | 9dpa | 1741.985241 | 1842.728156 | 1792.356699 | 0.080495073 |
| homeostatic | 9dpa | 41.31842942 | 22.2293411 | 31.77388526 | -0.894739787 |
| homeostatic | 9dpa | 72.73789708 | 59.34444126 | 66.04116917 | -0.3025572 |
| homeostatic | 9dpa | 28.61770153 | 13.1957325 | 20.90671702 | -1.11262033 |
| homeostatic | 9dpa | 27.57368989 | 22.6049438 | 25.08931685 | -0.272080565 |
| homeostatic | 9dpa | 20.29492574 | 57.1796649 | 38.73729532 | 1.492181348 |
| homeostatic | 9dpa | 9.706701443 | 33.80102903 | 21.75386524 | 1.800651505 |
| homeostatic | 9dpa | 38.64180615 | 70.73148154 | 54.68664385 | 0.873118109 |
| homeostatic | 9dpa | 32.03382812 | 50.2175728 | 41.12570046 | 0.647156196 |
| homeostatic | 9dpa | 25.60316051 | 9.016195943 | 17.30967823 | -1.498550713 |
| homeostatic | 9dpa | 182.2360556 | 147.599169 | 164.9176123 | -0.30588298 |
| homeostatic | 9dpa | 79.64958999 | 28.49251959 | 54.07105479 | -1.483662133 |
| homeostatic | 9dpa | 1538.96323 | 1501.319975 | 1520.141602 | -0.037029153 |
| homeostatic | 9dpa | 327.6223692 | 294.8774564 | 311.2499128 | -0.148755929 |
| homeostatic | 9dpa | 51.67840608 | 33.86653594 | 42.77247101 | -0.609518843 |
| homeostatic | 9dpa | 34.24591438 | 18.0246897 | 26.13530204 | -0.925820769 |
| homeostatic | 9dpa | 97.22905919 | 91.77827796 | 94.50366858 | -0.093958008 |
| homeostatic | 9dpa | 101.2961752 | 80.00459162 | 90.65038338 | -0.342397199 |
| homeostatic | 9dpa | 26.38369977 | 12.0063783 | 19.19503903 | -1.139468461 |
| homeostatic | 9dpa | 80.56095774 | 74.72515256 | 77.64305515 | -0.111964698 |
| homeostatic | 9dpa | 661.5971525 | 691.6626408 | 676.6298966 | 0.067399504 |
| homeostatic | 9dpa | 346.9237525 | 366.3176131 | 356.6206828 | 0.076558873 |
| homeostatic | 9dpa | 81.69624614 | 23.54228941 | 52.61926777 | -1.79338174 |

| | | | | | |
|---|---|---|---|---|---|
| homeostatic | 9dpa | 15.33394389 | 53.2630954 | 34.29851964 | 1.794717055 |
| homeostatic | 9dpa | 99.19225983 | 93.90401448 | 96.54813715 | -0.086373396 |
| homeostatic | 9dpa | 55.56489152 | 40.40681015 | 47.98585084 | -0.453450009 |
| homeostatic | 9dpa | 74.58277236 | 49.5820159 | 62.08239413 | -0.590800503 |
| homeostatic | 9dpa | 33.19738657 | 29.46892629 | 31.33315643 | -0.183133602 |
| homeostatic | 9dpa | 83.90117875 | 95.73920428 | 89.82019152 | 0.189566157 |
| homeostatic | 9dpa | 157.5979865 | 124.053869 | 140.8259278 | -0.34305434 |
| homeostatic | 9dpa | 67.67806529 | 53.39029337 | 60.53417933 | -0.346210629 |
| homeostatic | 9dpa | 284.9919432 | 252.4648957 | 268.7284195 | -0.172174065 |
| homeostatic | 9dpa | 24.37171946 | 18.1177489 | 21.24473418 | -0.411918921 |
| homeostatic | 9dpa | 104.0001152 | 45.60500396 | 74.80255959 | -1.18919714 |
| homeostatic | 9dpa | 94.73232889 | 105.0861883 | 99.9092586 | 0.141744822 |
| homeostatic | 9dpa | 18.00379824 | 5.195169537 | 11.59948389 | -1.799892314 |
| homeostatic | 9dpa | 113.0920328 | 95.26752441 | 104.1797786 | -0.25383995 |
| homeostatic | 9dpa | 64.27266922 | 50.44539371 | 57.35903146 | -0.347285418 |
| homeostatic | 9dpa | 119.0563934 | 79.59182657 | 99.32411 | -0.580518704 |
| homeostatic | 9dpa | 60.7237593 | 22.17395527 | 41.44885729 | -1.452144865 |
| homeostatic | 9dpa | 50.21169178 | 56.97842785 | 53.59505981 | 0.183450989 |
| homeostatic | 9dpa | 18.49093234 | 64.06587961 | 41.27840598 | 1.791627745 |
| homeostatic | 9dpa | 33.82935796 | 9.779142658 | 21.80425031 | -1.794082206 |
| homeostatic | 9dpa | 135.1554216 | 88.67943477 | 111.9174282 | -0.607762103 |
| homeostatic | 9dpa | 202.0066608 | 242.6238001 | 222.3152304 | 0.263679986 |
| homeostatic | 9dpa | 48.77247128 | 43.99991241 | 46.38619184 | -0.147641465 |
| homeostatic | 9dpa | 54.52375809 | 44.13551164 | 49.32963487 | -0.302183295 |
| homeostatic | 9dpa | 24.44499279 | 7.012596844 | 15.72879482 | -1.795142493 |
| homeostatic | 9dpa | 29.10288054 | 43.16580609 | 36.13434332 | 0.569109978 |
| homeostatic | 9dpa | 63.02225038 | 52.09248939 | 57.55736988 | -0.278611046 |
| homeostatic | 9dpa | 584.9399312 | 376.7737662 | 480.8568487 | -0.634628707 |
| homeostatic | 9dpa | 35.24693193 | 22.54801697 | 28.89747445 | -0.64842635 |
| homeostatic | 9dpa | 180.4775801 | 171.8149104 | 176.1462452 | -0.063131989 |
| homeostatic | 9dpa | 85.9267464 | 62.34106787 | 74.13390713 | -0.463134347 |
| homeostatic | 9dpa | 20.05922002 | 30.31749849 | 25.18835925 | 0.596147658 |
| homeostatic | 9dpa | 2941.123967 | 3020.917086 | 2981.020526 | 0.039352129 |
| homeostatic | 9dpa | 30.99607038 | 25.44698155 | 28.22152597 | -0.278920958 |
| homeostatic | 9dpa | 8.34346947 | 28.95588561 | 18.64967754 | 1.792288439 |
| homeostatic | 9dpa | 137.3193488 | 159.6324525 | 148.4759007 | 0.21651147 |
| homeostatic | 9dpa | 37.09313136 | 82.85874252 | 59.97593694 | 1.15955262 |
| homeostatic | 9dpa | 73.3980337 | 137.6421216 | 105.5200777 | 0.906574391 |
| homeostatic | 9dpa | 200.3480647 | 180.5692885 | 190.4586766 | -0.15133323 |
| homeostatic | 9dpa | 113.7994005 | 60.2550725 | 87.02723649 | -0.916199247 |
| homeostatic | 9dpa | 4606.274832 | 4791.182355 | 4698.728593 | 0.056789033 |
| homeostatic | 9dpa | 23.65322519 | 44.2847807 | 33.96900295 | 0.902775305 |
| homeostatic | 9dpa | 1008.379867 | 915.724986 | 962.0524267 | -0.140299657 |
| homeostatic | 9dpa | 1061.253297 | 1266.746265 | 1163.999781 | 0.254851461 |
| homeostatic | 9dpa | 18.10759071 | 28.19195577 | 23.14977324 | 0.639646486 |

| | | | | | |
|---|---|---|---|---|---|
| homeostatic | 9dpa | 102.5311882 | 121.0756484 | 111.8034183 | 0.235394885 |
| homeostatic | 9dpa | 105.4500399 | 93.79653604 | 99.62328797 | -0.170426412 |
| homeostatic | 9dpa | 931.4773663 | 1058.176653 | 994.8270096 | 0.184564559 |
| homeostatic | 9dpa | 104.8269846 | 95.35836438 | 100.0926745 | -0.143609923 |
| homeostatic | 9dpa | 17.30103912 | 31.32040236 | 24.31072074 | 0.857642228 |
| homeostatic | 9dpa | 210.153442 | 132.2595917 | 171.2065169 | -0.66845289 |
| homeostatic | 9dpa | 226.7450397 | 187.9168604 | 207.33095 | -0.274028592 |
| homeostatic | 9dpa | 313.1387361 | 299.7990495 | 306.4688928 | -0.069243599 |
| homeostatic | 9dpa | 190.7926687 | 224.2167547 | 207.5047117 | 0.23425329 |
| homeostatic | 9dpa | 55.59764315 | 125.2186584 | 90.40815076 | 1.170802771 |
| homeostatic | 9dpa | 212.6838165 | 234.0606056 | 223.372211 | 0.138393113 |
| homeostatic | 9dpa | 193.6636091 | 228.5285436 | 211.0960764 | 0.237304789 |
| homeostatic | 9dpa | 3585.625329 | 3468.307869 | 3526.966599 | -0.047746506 |
| homeostatic | 9dpa | 87.87992755 | 82.38321327 | 85.13157041 | -0.103924797 |
| homeostatic | 9dpa | 43.51769272 | 37.6703405 | 40.59401661 | -0.216248395 |
| homeostatic | 9dpa | 361.3179882 | 343.4724056 | 352.3951969 | -0.077848555 |
| homeostatic | 9dpa | 65.63930908 | 59.81964446 | 62.72947677 | -0.130829386 |
| homeostatic | 9dpa | 39.89725239 | 46.10660242 | 43.0019274 | 0.211236078 |
| homeostatic | 9dpa | 47.93472564 | 36.7629146 | 42.34882012 | -0.392404279 |
| homeostatic | 9dpa | 12.62795379 | 43.55890947 | 28.09343163 | 1.785141113 |
| homeostatic | 9dpa | 434.429459 | 447.5087657 | 440.9691123 | 0.039268832 |
| homeostatic | 9dpa | 138.7117515 | 119.63464 | 129.1731958 | -0.215067771 |
| homeostatic | 9dpa | 59.11588529 | 53.10759984 | 56.11174257 | -0.152541663 |
| homeostatic | 9dpa | 46.20016391 | 103.7564056 | 74.97828477 | 1.168038244 |
| homeostatic | 9dpa | 28.19240384 | 14.84718099 | 21.51979242 | -0.925109302 |
| homeostatic | 9dpa | 547.4473749 | 487.7714175 | 517.6093962 | -0.16599686 |
| homeostatic | 9dpa | 38.82144702 | 51.38480982 | 45.10312842 | 0.407088761 |
| homeostatic | 9dpa | 712.5486053 | 692.3506521 | 702.4496287 | -0.045101218 |
| homeostatic | 9dpa | 34.00683409 | 38.94185554 | 36.47434481 | 0.194826546 |
| homeostatic | 9dpa | 99.10051634 | 83.99652637 | 91.54852136 | -0.237952682 |
| homeostatic | 9dpa | 24.85232448 | 20.37663085 | 22.61447766 | -0.284138867 |
| homeostatic | 9dpa | 47.95413066 | 26.20046222 | 37.07729644 | -0.869194191 |
| homeostatic | 9dpa | 165.3210039 | 137.3949982 | 151.358001 | -0.26698594 |
| homeostatic | 9dpa | 30.20835999 | 13.98970747 | 22.09903373 | -1.106114312 |
| homeostatic | 9dpa | 463.0369947 | 476.410794 | 469.7238944 | 0.03896437 |
| homeostatic | 9dpa | 87.1550627 | 79.19315455 | 83.17410862 | -0.138051747 |
| homeostatic | 9dpa | 29.39521892 | 65.99693389 | 47.6960764 | 1.166442676 |
| homeostatic | 9dpa | 13.77105605 | 37.39984648 | 25.58545126 | 1.441111262 |
| homeostatic | 9dpa | 45.00908364 | 36.55371423 | 40.78139894 | -0.311007727 |
| homeostatic | 9dpa | 31.15196828 | 19.47975829 | 25.31586329 | -0.673088405 |
| homeostatic | 9dpa | 27.78372444 | 14.17816982 | 20.98094713 | -0.971739911 |
| homeostatic | 9dpa | 125.2778211 | 116.2011989 | 120.73951 | -0.106284081 |
| homeostatic | 9dpa | 21.89455454 | 32.28245267 | 27.0885036 | 0.562408192 |
| homeostatic | 9dpa | 235.7761186 | 272.5089025 | 254.1425106 | 0.205409559 |
| homeostatic | 9dpa | 318.0946984 | 297.8949629 | 307.9948307 | -0.089903552 |

| | | | | | |
|---|---|---|---|---|---|
| homeostatic | 9dpa | 159.1874183 | 142.7683907 | 150.9779045 | -0.15763139 |
| homeostatic | 9dpa | 20.54071272 | 55.7894711 | 38.16509191 | 1.441083644 |
| homeostatic | 9dpa | 109.349704 | 72.62395056 | 90.98682728 | -0.59077064 |
| homeostatic | 9dpa | 332.8366373 | 185.3309504 | 259.0837938 | -0.844909931 |
| homeostatic | 9dpa | 255.3654651 | 192.6826026 | 224.0240339 | -0.406417925 |
| homeostatic | 9dpa | 23.92866748 | 53.06458188 | 38.49662468 | 1.147656735 |
| homeostatic | 9dpa | 61.66934907 | 159.8069763 | 110.7381627 | 1.373989485 |
| homeostatic | 9dpa | 70.80676011 | 32.38942115 | 51.59809063 | -1.128578681 |
| homeostatic | 9dpa | 70.80676011 | 32.38942115 | 51.59809063 | -1.128578681 |
| homeostatic | 9dpa | 54.08932176 | 68.90736951 | 61.49834563 | 0.346007392 |
| homeostatic | 9dpa | 38.10617196 | 19.7204154 | 28.91329368 | -0.952892074 |
| homeostatic | 9dpa | 35.10026471 | 22.32917857 | 28.71472164 | -0.642558887 |
| homeostatic | 9dpa | 205.6327919 | 159.0403748 | 182.3365834 | -0.371038347 |
| homeostatic | 9dpa | 36.98051879 | 67.89761493 | 52.43906686 | 0.876549232 |
| homeostatic | 9dpa | 25.44203079 | 46.16037779 | 35.80120429 | 0.859863843 |
| homeostatic | 9dpa | 229.088139 | 291.1080623 | 260.0981007 | 0.344576304 |
| homeostatic | 9dpa | 718.0427674 | 740.3143516 | 729.1785595 | 0.044194486 |
| homeostatic | 9dpa | 33.92097524 | 37.69451954 | 35.80774739 | 0.150576814 |
| homeostatic | 9dpa | 1180.636883 | 1070.104806 | 1125.370845 | -0.141032324 |
| homeostatic | 9dpa | 125.7850471 | 133.6927241 | 129.7388856 | 0.083179003 |
| homeostatic | 9dpa | 156.898315 | 201.5821285 | 179.2402218 | 0.361043724 |
| homeostatic | 9dpa | 96.39902395 | 150.6366585 | 123.5178412 | 0.643064712 |
| homeostatic | 9dpa | 61.47366314 | 57.07276966 | 59.2732164 | -0.113348966 |
| homeostatic | 9dpa | 285.7853507 | 267.2795251 | 276.5324379 | -0.100656322 |
| homeostatic | 9dpa | 2013.968575 | 2069.199654 | 2041.584114 | 0.041060863 |
| homeostatic | 9dpa | 160.7242556 | 87.86472884 | 124.2944922 | -0.871084264 |
| homeostatic | 9dpa | 136.4206211 | 103.1600311 | 119.7903261 | -0.406324211 |
| homeostatic | 9dpa | 65.17837164 | 36.22356624 | 50.70096894 | -0.847999481 |
| homeostatic | 9dpa | 86.80151224 | 109.3131384 | 98.05732532 | 0.336629455 |
| homeostatic | 9dpa | 19.31091332 | 29.0612596 | 24.18608646 | 0.584573066 |
| homeostatic | 9dpa | 21.83140215 | 14.48893497 | 18.16016856 | -0.593659173 |
| homeostatic | 9dpa | 9.737479679 | 33.40328755 | 21.57038361 | 1.779105999 |
| homeostatic | 9dpa | 109.349941 | 118.7895963 | 114.0697686 | 0.123789253 |
| homeostatic | 9dpa | 15.93138646 | 34.35683722 | 25.14411184 | 1.109660039 |
| homeostatic | 9dpa | 7113.649983 | 6774.330026 | 6943.990004 | -0.070240589 |
| homeostatic | 9dpa | 89.24505976 | 26.04678828 | 57.64592402 | -1.77505826 |
| homeostatic | 9dpa | 73.10424801 | 46.02033661 | 59.56229231 | -0.670853826 |
| homeostatic | 9dpa | 88.37811772 | 78.6797909 | 83.52895431 | -0.160731368 |
| homeostatic | 9dpa | 1511.887352 | 1604.848455 | 1558.367903 | 0.086823179 |
| homeostatic | 9dpa | 42.50369968 | 65.46077058 | 53.98223513 | 0.623024456 |
| homeostatic | 9dpa | 30.80697412 | 8.977175058 | 19.89207459 | -1.778324347 |
| homeostatic | 9dpa | 59.54340242 | 65.66313243 | 62.60326743 | 0.13664207 |
| homeostatic | 9dpa | 73.7268257 | 66.39989156 | 70.06335863 | -0.144874058 |
| homeostatic | 9dpa | 175.2597805 | 191.9277217 | 183.5937511 | 0.124178677 |
| homeostatic | 9dpa | 35.54541296 | 53.62324828 | 44.58433062 | 0.591522145 |

| | | | | | |
|---|---|---|---|---|---|
| homeostatic | 9dpa | 33.30205883 | 11.91833011 | 22.61019447 | -1.486704761 |
| homeostatic | 9dpa | 92.48710155 | 101.1971815 | 96.84214151 | 0.125618733 |
| homeostatic | 9dpa | 17.32183824 | 5.008997746 | 11.16541799 | -1.781922369 |
| homeostatic | 9dpa | 17.32183824 | 5.008997746 | 11.16541799 | -1.781922369 |
| homeostatic | 9dpa | 17.32183824 | 5.008997746 | 11.16541799 | -1.781922369 |
| homeostatic | 9dpa | 400.03892 | 377.2489237 | 388.6439218 | -0.083469663 |
| homeostatic | 9dpa | 58.2684549 | 51.55495718 | 54.91170604 | -0.182241163 |
| homeostatic | 9dpa | 23.29169423 | 8.268450711 | 15.78007247 | -1.493222568 |
| homeostatic | 9dpa | 507.0743153 | 523.7877213 | 515.4310183 | 0.051722036 |
| homeostatic | 9dpa | 126.5884218 | 94.84014563 | 110.7142837 | -0.416513269 |
| homeostatic | 9dpa | 36.09628151 | 39.70046014 | 37.89837083 | 0.129353589 |
| homeostatic | 9dpa | 79.36611022 | 99.80582852 | 89.58596937 | 0.329680157 |
| homeostatic | 9dpa | 32.41785321 | 27.10393901 | 29.76089611 | -0.262735815 |
| homeostatic | 9dpa | 724.7409477 | 747.6586127 | 736.1997802 | 0.041277964 |
| homeostatic | 9dpa | 28.29325221 | 42.41281571 | 35.35303396 | 0.583649261 |
| homeostatic | 9dpa | 234.2156761 | 264.8145869 | 249.5151315 | 0.174787831 |
| homeostatic | 9dpa | 20.91748177 | 13.56469938 | 17.24109058 | -0.625787108 |
| homeostatic | 9dpa | 32.38775236 | 35.61299745 | 34.0003749 | 0.140819248 |
| homeostatic | 9dpa | 23.33752562 | 28.03051822 | 25.68402192 | 0.260190051 |
| homeostatic | 9dpa | 233.4421144 | 212.4130539 | 222.9275842 | -0.139000286 |
| homeostatic | 9dpa | 183.4951864 | 233.2135093 | 208.3543478 | 0.344480371 |
| homeostatic | 9dpa | 34.27325258 | 38.52672087 | 36.39998672 | 0.157576535 |
| homeostatic | 9dpa | 69.94894679 | 32.19090305 | 51.06992492 | -1.117969333 |
| homeostatic | 9dpa | 144.1221152 | 154.2947121 | 149.2084137 | 0.106250607 |
| homeostatic | 9dpa | 69.33358174 | 20.29895174 | 44.81626674 | -1.771113305 |
| homeostatic | 9dpa | 22.39095268 | 27.23064612 | 24.8107994 | 0.28540868 |
| homeostatic | 9dpa | 601.4995113 | 622.0064007 | 611.752956 | 0.048898371 |
| homeostatic | 9dpa | 39.0925355 | 58.68014462 | 48.88634006 | 0.586168966 |
| homeostatic | 9dpa | 136.9706654 | 115.1069402 | 126.0388028 | -0.24850209 |
| homeostatic | 9dpa | 191.2718518 | 210.5029557 | 200.8874037 | 0.136072482 |
| homeostatic | 9dpa | 1987.989685 | 2060.609529 | 2024.299607 | 0.052705423 |
| homeostatic | 9dpa | 40.38429158 | 17.69432214 | 29.03930686 | -1.189882999 |
| homeostatic | 9dpa | 13.18261521 | 23.85053679 | 18.516576 | 0.85987478 |
| homeostatic | 9dpa | 87.75669829 | 131.8555682 | 109.8061333 | 0.58655238 |
| homeostatic | 9dpa | 87.75669829 | 131.8555682 | 109.8061333 | 0.58655238 |
| homeostatic | 9dpa | 97.94618143 | 104.849143 | 101.3976622 | 0.10180759 |
| homeostatic | 9dpa | 14.43194719 | 49.27309689 | 31.85252204 | 1.770473663 |
| homeostatic | 9dpa | 17.22441242 | 30.70940187 | 23.96690714 | 0.834823326 |
| homeostatic | 9dpa | 18.1699217 | 32.91754052 | 25.54373111 | 0.856055338 |
| homeostatic | 9dpa | 21.04633094 | 71.73274822 | 46.38953958 | 1.768952639 |
| homeostatic | 9dpa | 39.62114738 | 36.15460188 | 37.88787463 | -0.135461153 |
| homeostatic | 9dpa | 58.99342849 | 26.95277563 | 42.97310206 | -1.130060458 |
| homeostatic | 9dpa | 67.00265867 | 106.1264254 | 86.56454204 | 0.661881719 |
| homeostatic | 9dpa | 56.30008873 | 75.29085617 | 65.79547245 | 0.421832469 |
| homeostatic | 9dpa | 25.0441871 | 7.323484916 | 16.18383601 | -1.773255474 |

| | | | | | |
|---|---|---|---|---|---|
| homeostatic | 9dpa | 10.2613701 | 29.28602552 | 19.77369781 | 1.512985122 |
| homeostatic | 9dpa | 26.09793078 | 33.7550723 | 29.92650154 | 0.372565143 |
| homeostatic | 9dpa | 110.0659768 | 95.08134314 | 102.57366 | -0.20737659 |
| homeostatic | 9dpa | 48.60973824 | 36.18188695 | 42.39581259 | -0.421027656 |
| homeostatic | 9dpa | 98.23398623 | 149.6865256 | 123.9602559 | 0.608307774 |
| homeostatic | 9dpa | 35.51953102 | 29.4519681 | 32.48574956 | -0.266100066 |
| homeostatic | 9dpa | 256.4659896 | 290.5790676 | 273.5225286 | 0.177017785 |
| homeostatic | 9dpa | 41.18718807 | 52.0412175 | 46.61420279 | 0.337220579 |
| homeostatic | 9dpa | 19.39586831 | 10.68991242 | 15.04289037 | -0.85718302 |
| homeostatic | 9dpa | 42.69010723 | 56.25353468 | 49.47182096 | 0.394246807 |
| homeostatic | 9dpa | 12.47189982 | 42.49062831 | 27.48126407 | 1.769053389 |
| homeostatic | 9dpa | 46.92096127 | 21.76079308 | 34.34087717 | -1.105928608 |
| homeostatic | 9dpa | 521.2323286 | 557.2607407 | 539.2465346 | 0.096470637 |
| homeostatic | 9dpa | 38.9949482 | 25.43830712 | 32.21662766 | -0.624126227 |
| homeostatic | 9dpa | 1297.027305 | 1122.252231 | 1209.639768 | -0.208110006 |
| homeostatic | 9dpa | 891.1627492 | 837.973309 | 864.5680291 | -0.087168381 |
| homeostatic | 9dpa | 42.90245771 | 35.88150293 | 39.39198032 | -0.26851226 |
| homeostatic | 9dpa | 312.9141444 | 294.5067003 | 303.7104223 | -0.083759108 |
| homeostatic | 9dpa | 30.7904465 | 28.03001421 | 29.41023035 | -0.15047256 |
| homeostatic | 9dpa | 21.2092886 | 6.177763887 | 13.69352624 | -1.772555994 |
| homeostatic | 9dpa | 212.165448 | 102.2552339 | 157.210341 | -1.052736294 |
| homeostatic | 9dpa | 2756.691035 | 2975.781241 | 2866.236138 | 0.110605791 |
| homeostatic | 9dpa | 422.8604267 | 447.5045145 | 435.1824706 | 0.084566418 |
| homeostatic | 9dpa | 23.49170874 | 51.99596419 | 37.74383646 | 1.144897739 |
| homeostatic | 9dpa | 58.15583569 | 44.79236307 | 51.47409938 | -0.375709793 |
| homeostatic | 9dpa | 192.3985793 | 128.6737757 | 160.5361775 | -0.57936738 |
| homeostatic | 9dpa | 96.91998795 | 51.38209471 | 74.15104133 | -0.915402933 |
| homeostatic | 9dpa | 10.62811187 | 29.09348638 | 19.86079912 | 1.451739909 |
| homeostatic | 9dpa | 10405.14836 | 9987.858983 | 10196.50367 | -0.059175342 |
| homeostatic | 9dpa | 34.05418304 | 12.3761775 | 23.21518027 | -1.458708988 |
| homeostatic | 9dpa | 15.33004353 | 52.12815775 | 33.72910064 | 1.766172551 |
| homeostatic | 9dpa | 228.1091815 | 240.0199541 | 234.0645678 | 0.066873118 |
| homeostatic | 9dpa | 52.67030222 | 63.62531865 | 58.14781044 | 0.271536435 |
| homeostatic | 9dpa | 39.4681297 | 71.7831318 | 55.62563075 | 0.863823448 |
| homeostatic | 9dpa | 1043.394841 | 975.6509124 | 1009.522877 | -0.096875322 |
| homeostatic | 9dpa | 39.19941342 | 22.13643027 | 30.66792185 | -0.820855667 |
| homeostatic | 9dpa | 20.22231726 | 30.64667865 | 25.43449795 | 0.595030977 |
| homeostatic | 9dpa | 54.94370028 | 36.38835273 | 45.6660265 | -0.592707104 |
| homeostatic | 9dpa | 65.9112737 | 52.81708484 | 59.36417927 | -0.32229882 |
| homeostatic | 9dpa | 41.59064355 | 53.04163954 | 47.31614154 | 0.355638696 |
| homeostatic | 9dpa | 80.33480114 | 74.17007555 | 77.25243834 | -0.126488114 |
| homeostatic | 9dpa | 1178.316702 | 1140.318425 | 1159.317563 | -0.047158083 |
| homeostatic | 9dpa | 43.82419971 | 24.3950395 | 34.10961961 | -0.843660983 |
| homeostatic | 9dpa | 13.04059172 | 17.94389119 | 15.49224146 | 0.451130977 |
| homeostatic | 9dpa | 220.6694518 | 248.6016039 | 234.6355279 | 0.170965524 |

| | | | | | |
|---|---|---|---|---|---|
| homeostatic | 9dpa | 66.18000747 | 79.71547259 | 72.94774003 | 0.263960656 |
| homeostatic | 9dpa | 156.653894 | 102.8112806 | 129.7325873 | -0.606893471 |
| homeostatic | 9dpa | 230.4823821 | 175.4447517 | 202.9635669 | -0.394859874 |
| homeostatic | 9dpa | 128.7446894 | 135.8819556 | 132.3133225 | 0.073189301 |
| homeostatic | 9dpa | 76.44131228 | 27.86211798 | 52.15171513 | -1.456040059 |
| homeostatic | 9dpa | 57.36206808 | 69.39187181 | 63.37696995 | 0.269494458 |
| homeostatic | 9dpa | 41.50991979 | 31.96584175 | 36.73788077 | -0.376786861 |
| homeostatic | 9dpa | 53.61839094 | 48.82327915 | 51.22083505 | -0.12904799 |
| homeostatic | 9dpa | 86.15824875 | 69.12756699 | 77.64290787 | -0.317411954 |
| homeostatic | 9dpa | 103.4562336 | 126.4908056 | 114.9735196 | 0.288733444 |
| homeostatic | 9dpa | 1192.026236 | 1226.569236 | 1209.297736 | 0.042421922 |
| homeostatic | 9dpa | 79.94319711 | 69.6286771 | 74.7859371 | -0.189308718 |
| homeostatic | 9dpa | 31.68669765 | 14.51902412 | 23.10286089 | -1.121026873 |
| homeostatic | 9dpa | 332.8046484 | 283.3147175 | 308.0596829 | -0.232324239 |
| homeostatic | 9dpa | 18.6337231 | 5.500767745 | 12.06724542 | -1.767458427 |
| homeostatic | 9dpa | 14.43282457 | 25.97039203 | 20.2016083 | 0.849656851 |
| homeostatic | 9dpa | 4713.79249 | 4886.354898 | 4800.073694 | 0.051719161 |
| homeostatic | 9dpa | 72.22836255 | 62.88992026 | 67.5591414 | -0.189744703 |
| homeostatic | 9dpa | 4616.658572 | 4807.170772 | 4711.914672 | 0.05866977 |
| homeostatic | 9dpa | 27.88345571 | 12.75703824 | 20.32024697 | -1.127446007 |
| homeostatic | 9dpa | 487.1003689 | 436.77717 | 461.9387694 | -0.155667053 |
| homeostatic | 9dpa | 2393.039816 | 2302.146877 | 2347.593346 | -0.055154217 |
| homeostatic | 9dpa | 121.8217763 | 112.3121658 | 117.066971 | -0.124795539 |
| homeostatic | 9dpa | 1537.339058 | 1442.241644 | 1489.790351 | -0.091128057 |
| homeostatic | 9dpa | 141.3069468 | 175.6173088 | 158.4621278 | 0.312460991 |
| homeostatic | 9dpa | 4481.231747 | 4646.883805 | 4564.057776 | 0.05237018 |
| homeostatic | 9dpa | 431.2544203 | 414.6131821 | 422.9338012 | -0.058157265 |
| homeostatic | 9dpa | 7.666971945 | 26.07980263 | 16.87338729 | 1.763110389 |
| homeostatic | 9dpa | 24.76493271 | 15.1669363 | 19.9659345 | -0.711497954 |
| homeostatic | 9dpa | 297.945205 | 309.947923 | 303.946564 | 0.057732286 |
| homeostatic | 9dpa | 100.3996412 | 63.27306254 | 81.83635186 | -0.668539052 |
| homeostatic | 9dpa | 80.69937357 | 69.05050403 | 74.8749388 | -0.229402152 |
| homeostatic | 9dpa | 102.4012968 | 80.73442242 | 91.56785963 | -0.346505773 |
| homeostatic | 9dpa | 48.76511016 | 53.51984458 | 51.14247737 | 0.134338472 |
| homeostatic | 9dpa | 23.63293491 | 27.87871673 | 25.75582582 | 0.227870134 |
| homeostatic | 9dpa | 39.01367253 | 131.740217 | 85.37694477 | 1.755293958 |
| homeostatic | 9dpa | 26.33985272 | 58.64805793 | 42.49395532 | 1.155029364 |
| homeostatic | 9dpa | 111.3245629 | 80.35130788 | 95.83793538 | -0.465441136 |
| homeostatic | 9dpa | 28.93181367 | 13.11847449 | 21.02514408 | -1.143614292 |
| homeostatic | 9dpa | 839.7793961 | 657.935866 | 748.857631 | -0.35282767 |
| homeostatic | 9dpa | 81.47346783 | 114.1926532 | 97.83306052 | 0.485378571 |
| homeostatic | 9dpa | 50.80746119 | 63.88382297 | 57.34564208 | 0.32461576 |
| homeostatic | 9dpa | 347.4596255 | 361.7614376 | 354.6105315 | 0.059704587 |
| homeostatic | 9dpa | 55.07365272 | 16.30065997 | 35.68715635 | -1.756162904 |
| homeostatic | 9dpa | 21.8737211 | 12.34890543 | 17.11131326 | -0.820527517 |

| | | | | | |
|---|---|---|---|---|---|
| homeostatic | 9dpa | 11248.5575 | 12398.61499 | 11823.58624 | 0.140394533 |
| homeostatic | 9dpa | 506.4198045 | 534.7367688 | 520.5782867 | 0.077122906 |
| homeostatic | 9dpa | 78.07278313 | 97.3611904 | 87.71698677 | 0.314308254 |
| homeostatic | 9dpa | 127.4474532 | 134.9927737 | 131.2201135 | 0.088824678 |
| homeostatic | 9dpa | 284.8353131 | 304.0827716 | 294.4590423 | 0.098177096 |
| homeostatic | 9dpa | 69.90243365 | 107.2224806 | 88.56245714 | 0.616395728 |
| homeostatic | 9dpa | 69.90243365 | 107.2224806 | 88.56245714 | 0.616395728 |
| homeostatic | 9dpa | 241.2222755 | 264.919041 | 253.0706582 | 0.1383438 |
| homeostatic | 9dpa | 31.13671943 | 9.213416507 | 20.17506797 | -1.756473849 |
| homeostatic | 9dpa | 262.4912358 | 212.6582436 | 237.5747397 | -0.303499008 |
| homeostatic | 9dpa | 35.00225629 | 10.39033907 | 22.69629768 | -1.755532449 |
| homeostatic | 9dpa | 38.16686849 | 31.64397765 | 34.90542307 | -0.263884251 |
| homeostatic | 9dpa | 44.82689024 | 41.22272834 | 43.02480929 | -0.136168856 |
| homeostatic | 9dpa | 56.29389499 | 50.30355321 | 53.2987241 | -0.166376674 |
| homeostatic | 9dpa | 68.08783925 | 84.10101109 | 76.09442517 | 0.306863339 |
| homeostatic | 9dpa | 178.1426898 | 148.1879344 | 163.1653121 | -0.266495533 |
| homeostatic | 9dpa | 35.1327417 | 28.68037002 | 31.90655586 | -0.292460055 |
| homeostatic | 9dpa | 364.1985494 | 279.6709532 | 321.9347513 | -0.382420596 |
| homeostatic | 9dpa | 62.56213416 | 52.52662386 | 57.54437901 | -0.256713091 |
| homeostatic | 9dpa | 738.9323108 | 673.4819875 | 706.2071492 | -0.135312299 |
| homeostatic | 9dpa | 105.6108714 | 123.4127439 | 114.5118076 | 0.226060358 |
| homeostatic | 9dpa | 67.31672436 | 61.58339783 | 64.4500611 | -0.136631213 |
| homeostatic | 9dpa | 76.77415516 | 62.65938906 | 69.71677211 | -0.288663249 |
| homeostatic | 9dpa | 60.25941778 | 17.86542529 | 39.06242154 | -1.751702385 |
| homeostatic | 9dpa | 40.14053959 | 34.29292124 | 37.21673041 | -0.229744535 |
| homeostatic | 9dpa | 256.5084445 | 227.2442135 | 241.876329 | -0.174783519 |
| homeostatic | 9dpa | 499.4260227 | 435.6486929 | 467.5373578 | -0.197360044 |
| homeostatic | 9dpa | 748.5510782 | 719.5015488 | 734.0263135 | -0.057605628 |
| homeostatic | 9dpa | 25.72329337 | 68.98763272 | 47.35546305 | 1.423384061 |
| homeostatic | 9dpa | 632.387774 | 594.4330262 | 613.4104001 | -0.092036565 |
| homeostatic | 9dpa | 68.60754031 | 59.88690501 | 64.24722266 | -0.201967887 |
| homeostatic | 9dpa | 12.62795379 | 42.58639054 | 27.60717217 | 1.75186315 |
| homeostatic | 9dpa | 45.64901324 | 51.85920094 | 48.75410709 | 0.189664881 |
| homeostatic | 9dpa | 98.66304692 | 270.9779924 | 184.8205197 | 1.457498317 |
| homeostatic | 9dpa | 91.98613787 | 49.20601456 | 70.59607622 | -0.901090529 |
| homeostatic | 9dpa | 3872.53811 | 4293.076437 | 4082.807274 | 0.148558674 |
| homeostatic | 9dpa | 55.65268946 | 74.62209024 | 65.13738985 | 0.420825268 |
| homeostatic | 9dpa | 14062.64088 | 13547.12942 | 13804.88515 | -0.053911769 |
| homeostatic | 9dpa | 72.15989668 | 61.22573078 | 66.69281373 | -0.243715579 |
| homeostatic | 9dpa | 31.40561169 | 56.71878991 | 44.0622008 | 0.853260246 |
| homeostatic | 9dpa | 57.16521241 | 107.5028964 | 82.33405439 | 0.909622354 |
| homeostatic | 9dpa | 245.6824219 | 227.0860307 | 236.3842263 | -0.115191526 |
| homeostatic | 9dpa | 39.06537745 | 17.96669414 | 28.5160358 | -1.120766359 |
| homeostatic | 9dpa | 130.3680998 | 107.1813071 | 118.7747034 | -0.284843422 |
| homeostatic | 9dpa | 63.33827611 | 39.7449524 | 51.54161426 | -0.671666693 |

| | | | | | |
|---|---|---|---|---|---|
| homeostatic | 9dpa | 35.62171327 | 23.52426933 | 29.5729913 | -0.590931844 |
| homeostatic | 9dpa | 162.6364862 | 107.9863466 | 135.3114164 | -0.589682454 |
| homeostatic | 9dpa | 44.27152406 | 51.59639241 | 47.93395824 | 0.216715771 |
| homeostatic | 9dpa | 53.87959139 | 58.59056873 | 56.23508006 | 0.11028768 |
| homeostatic | 9dpa | 312.3415721 | 289.6547657 | 300.9981689 | -0.103666218 |
| homeostatic | 9dpa | 152.779806 | 171.0236328 | 161.9017194 | 0.159255356 |
| homeostatic | 9dpa | 41.02045688 | 50.03114585 | 45.52580136 | 0.286485212 |
| homeostatic | 9dpa | 51.38182297 | 94.75522605 | 73.06852451 | 0.882825822 |
| homeostatic | 9dpa | 179.0275646 | 169.5401657 | 174.2838651 | -0.079335855 |
| homeostatic | 9dpa | 68.40847064 | 20.36992417 | 44.38919741 | -1.745616569 |
| homeostatic | 9dpa | 161.3811773 | 106.7237026 | 134.05244 | -0.597091741 |
| homeostatic | 9dpa | 46.71979838 | 34.79076334 | 40.75528086 | -0.42800729 |
| homeostatic | 9dpa | 15.33004353 | 40.77674733 | 28.05339543 | 1.411127886 |
| homeostatic | 9dpa | 31.46149967 | 21.18872181 | 26.32511074 | -0.565241272 |
| homeostatic | 9dpa | 70.55595389 | 90.28591081 | 80.42093235 | 0.351548237 |
| homeostatic | 9dpa | 124.6935394 | 135.9563758 | 130.3249576 | 0.12211291 |
| homeostatic | 9dpa | 1294.09486 | 1241.692283 | 1267.893571 | -0.058014774 |
| homeostatic | 9dpa | 4050.913445 | 3551.864473 | 3801.388959 | -0.189634257 |
| homeostatic | 9dpa | 1109.612686 | 1153.042589 | 1131.327637 | 0.054836157 |
| homeostatic | 9dpa | 47.7293399 | 52.03694541 | 49.88314266 | 0.123149974 |
| homeostatic | 9dpa | 47.14306091 | 42.34497067 | 44.74401579 | -0.146507204 |
| homeostatic | 9dpa | 27.21513657 | 9.949412928 | 18.58227475 | -1.45216873 |
| homeostatic | 9dpa | 27.21513657 | 9.949412928 | 18.58227475 | -1.45216873 |
| homeostatic | 9dpa | 27.21513657 | 9.949412928 | 18.58227475 | -1.45216873 |
| homeostatic | 9dpa | 27.21513657 | 9.949412928 | 18.58227475 | -1.45216873 |
| homeostatic | 9dpa | 185.5969609 | 206.0357059 | 195.8163334 | 0.148178787 |
| homeostatic | 9dpa | 38.68657736 | 46.19733601 | 42.44195669 | 0.245949927 |
| homeostatic | 9dpa | 29.44317397 | 53.61442445 | 41.52879921 | 0.866752284 |
| homeostatic | 9dpa | 30.88981116 | 54.74621836 | 42.81801476 | 0.826591828 |
| homeostatic | 9dpa | 772.601581 | 808.2483941 | 790.4249876 | 0.065501846 |
| homeostatic | 9dpa | 168.8534904 | 190.4814478 | 179.6674691 | 0.168693448 |
| homeostatic | 9dpa | 35.95825811 | 31.6392358 | 33.79874696 | -0.169570323 |
| homeostatic | 9dpa | 50.76229294 | 57.62480735 | 54.19355015 | 0.176126076 |
| homeostatic | 9dpa | 8.314599878 | 22.60443074 | 15.45951531 | 1.442242139 |
| homeostatic | 9dpa | 334.0193749 | 386.2146011 | 360.116988 | 0.207530639 |
| homeostatic | 9dpa | 92.66438293 | 112.1688934 | 102.4166382 | 0.277159625 |
| homeostatic | 9dpa | 285.8240144 | 138.6509882 | 212.2375013 | -1.043776572 |
| homeostatic | 9dpa | 57.25414359 | 52.65584291 | 54.95499325 | -0.128599016 |
| homeostatic | 9dpa | 69.2266629 | 60.46138285 | 64.84402287 | -0.204798922 |
| homeostatic | 9dpa | 3720.215391 | 3809.915497 | 3765.065444 | 0.034275025 |
| homeostatic | 9dpa | 69.63133915 | 60.58785072 | 65.10959494 | -0.194692506 |
| homeostatic | 9dpa | 245.1963235 | 417.5517536 | 331.3740385 | 0.768409746 |
| homeostatic | 9dpa | 245.1963235 | 417.5517536 | 331.3740385 | 0.768409746 |
| homeostatic | 9dpa | 53.76532457 | 48.14108581 | 50.95320519 | -0.158351641 |
| homeostatic | 9dpa | 357.7883523 | 319.7127181 | 338.7505352 | -0.15999855 |

| | | | | | |
|---|---|---|---|---|---|
| homeostatic | 9dpa | 31.95941061 | 9.517095717 | 20.73825317 | -1.743340598 |
| homeostatic | 9dpa | 34.70814724 | 15.96311245 | 25.33562984 | -1.120595874 |
| homeostatic | 9dpa | 194.3940586 | 58.2748487 | 126.3344537 | -1.738120988 |
| homeostatic | 9dpa | 61.64922267 | 34.75258123 | 48.20090195 | -0.82546931 |
| homeostatic | 9dpa | 95.71794881 | 81.21576433 | 88.46685657 | -0.235830095 |
| homeostatic | 9dpa | 106.7668616 | 127.228453 | 116.9976573 | 0.251047327 |
| homeostatic | 9dpa | 39.017638 | 59.65012712 | 49.33388256 | 0.61257758 |
| homeostatic | 9dpa | 25.11827369 | 15.26687574 | 20.19257472 | -0.710124012 |
| homeostatic | 9dpa | 31.81141093 | 11.854628 | 21.83301946 | -1.41880543 |
| homeostatic | 9dpa | 40.89741465 | 109.8211363 | 75.35927547 | 1.425246387 |
| homeostatic | 9dpa | 333.8969568 | 296.101255 | 314.9991059 | -0.171174062 |
| homeostatic | 9dpa | 132.1372707 | 152.7550284 | 142.4461496 | 0.205855034 |
| homeostatic | 9dpa | 185.0947398 | 223.0517838 | 204.0732618 | 0.268469825 |
| homeostatic | 9dpa | 365.0661589 | 381.7932161 | 373.4296875 | 0.062979999 |
| homeostatic | 9dpa | 672.6580315 | 695.9984647 | 684.3282481 | 0.048131379 |
| homeostatic | 9dpa | 37.97816207 | 20.20324801 | 29.09070504 | -0.91526031 |
| homeostatic | 9dpa | 29.19748961 | 10.53670814 | 19.86709887 | -1.468344993 |
| homeostatic | 9dpa | 522.999636 | 552.0296965 | 537.5146663 | 0.079337443 |
| homeostatic | 9dpa | 1595.6029 | 1538.987928 | 1567.295414 | -0.052507814 |
| homeostatic | 9dpa | 37.08147774 | 11.1033481 | 24.09241292 | -1.739430797 |
| homeostatic | 9dpa | 26.67890813 | 14.93442245 | 20.80666529 | -0.83584165 |
| homeostatic | 9dpa | 25.27277855 | 16.8846345 | 21.07870653 | -0.582993996 |
| homeostatic | 9dpa | 86.76117923 | 48.27994047 | 67.52055985 | -0.84515133 |
| homeostatic | 9dpa | 21.61708321 | 47.1807125 | 34.39889785 | 1.126804542 |
| homeostatic | 9dpa | 157.4587306 | 166.4424268 | 161.9505787 | 0.086976016 |
| homeostatic | 9dpa | 71.05829763 | 53.5574925 | 62.30789507 | -0.410803227 |
| homeostatic | 9dpa | 43.05569405 | 39.59812288 | 41.32690847 | -0.127496864 |
| homeostatic | 9dpa | 19.57625898 | 34.50299918 | 27.03962908 | 0.817395205 |
| homeostatic | 9dpa | 37.62964145 | 11.3071337 | 24.46838757 | -1.738134629 |
| homeostatic | 9dpa | 100.4790956 | 108.9904571 | 104.7347763 | 0.121877498 |
| homeostatic | 9dpa | 62.95224796 | 42.69859241 | 52.82542018 | -0.558211089 |
| homeostatic | 9dpa | 157.7239767 | 186.5354324 | 172.1297045 | 0.237828779 |
| homeostatic | 9dpa | 80.48892073 | 73.41131761 | 76.95011917 | -0.14020429 |
| homeostatic | 9dpa | 140.852588 | 196.3056625 | 168.5791252 | 0.477781454 |
| homeostatic | 9dpa | 39.6148628 | 25.54830387 | 32.58158334 | -0.632296425 |
| homeostatic | 9dpa | 137.503753 | 169.2741769 | 153.388965 | 0.300142869 |
| homeostatic | 9dpa | 115.7226131 | 142.945023 | 129.333818 | 0.300765989 |
| homeostatic | 9dpa | 25.54817445 | 9.310958854 | 17.42956665 | -1.456080149 |
| homeostatic | 9dpa | 30.96626125 | 25.82390176 | 28.3950815 | -0.280510012 |
| homeostatic | 9dpa | 226.3515318 | 208.9436937 | 217.6476128 | -0.112646339 |
| homeostatic | 9dpa | 56.29356648 | 51.62205645 | 53.95781147 | -0.128566347 |
| homeostatic | 9dpa | 178.4513411 | 169.4163307 | 173.9338359 | -0.085297825 |
| homeostatic | 9dpa | 64.85274246 | 98.39095097 | 81.62184672 | 0.601413283 |
| homeostatic | 9dpa | 343.5140753 | 357.8233989 | 350.6687371 | 0.059886654 |
| homeostatic | 9dpa | 46.32782628 | 34.5667154 | 40.44727084 | -0.415588975 |

| | | | | | |
|---|---|---|---|---|---|
| homeostatic | 9dpa | 1215.992645 | 1096.793943 | 1156.393294 | -0.149529299 |
| homeostatic | 9dpa | 27.7334327 | 61.39953701 | 44.56648485 | 1.146695805 |
| homeostatic | 9dpa | 651.7281953 | 733.5765201 | 692.6523577 | 0.16935648 |
| homeostatic | 9dpa | 8.574431124 | 28.59696849 | 18.58569981 | 1.73667021 |
| homeostatic | 9dpa | 273.3386474 | 294.2124555 | 283.7755514 | 0.109775602 |
| homeostatic | 9dpa | 189.7053322 | 177.3409828 | 183.5231575 | -0.094007151 |
| homeostatic | 9dpa | 34.66928299 | 12.94425987 | 23.80677143 | -1.421951174 |
| homeostatic | 9dpa | 54.37639335 | 46.51556031 | 50.44597683 | -0.221939692 |
| homeostatic | 9dpa | 131.4745177 | 143.3754908 | 137.4250042 | 0.13319413 |
| homeostatic | 9dpa | 138.2671143 | 160.1150338 | 149.191074 | 0.20716714 |
| homeostatic | 9dpa | 38.53017151 | 33.80958068 | 36.1698761 | -0.178730812 |
| homeostatic | 9dpa | 136.1881046 | 104.3778609 | 120.2829828 | -0.386070838 |
| homeostatic | 9dpa | 81.35825287 | 88.37418552 | 84.86621919 | 0.131678621 |
| homeostatic | 9dpa | 158.5999579 | 193.4286226 | 176.0142902 | 0.28691312 |
| homeostatic | 9dpa | 50.48255951 | 77.49434875 | 63.98845413 | 0.619922181 |
| homeostatic | 9dpa | 5911.63659 | 5736.730832 | 5824.183711 | -0.042811154 |
| homeostatic | 9dpa | 42.32496573 | 48.76180822 | 45.54338698 | 0.199639197 |
| homeostatic | 9dpa | 104.2124428 | 79.62071537 | 91.91657907 | -0.392444784 |
| homeostatic | 9dpa | 49.02522594 | 72.80712303 | 60.91617449 | 0.57252745 |
| homeostatic | 9dpa | 221.0693771 | 253.9932359 | 237.5313065 | 0.201075515 |
| homeostatic | 9dpa | 22.17800777 | 59.3923601 | 40.78518394 | 1.420329445 |
| homeostatic | 9dpa | 153.4749611 | 133.073606 | 143.2742836 | -0.209075577 |
| homeostatic | 9dpa | 48.91932655 | 38.09266419 | 43.50599537 | -0.357264593 |
| homeostatic | 9dpa | 27.91053321 | 17.36565079 | 22.638092 | -0.672726056 |
| homeostatic | 9dpa | 10.2613701 | 27.49374589 | 18.877558 | 1.422717106 |
| homeostatic | 9dpa | 119.799725 | 132.5728825 | 126.1863038 | 0.145669086 |
| homeostatic | 9dpa | 284.5092108 | 255.8056395 | 270.1574251 | -0.151610416 |
| homeostatic | 9dpa | 132.3482719 | 72.17385814 | 102.261065 | -0.876075729 |
| homeostatic | 9dpa | 136.4658729 | 91.19750853 | 113.8316907 | -0.580514735 |
| homeostatic | 9dpa | 60.94004528 | 51.86672592 | 56.4033856 | -0.232110426 |
| homeostatic | 9dpa | 155.3435378 | 117.1826338 | 136.2630858 | -0.405649011 |
| homeostatic | 9dpa | 74.47830433 | 79.00463873 | 76.74147153 | 0.087073427 |
| homeostatic | 9dpa | 79.73013292 | 68.09922484 | 73.91467888 | -0.236464929 |
| homeostatic | 9dpa | 42.01769864 | 37.39803811 | 39.70786837 | -0.170489138 |
| homeostatic | 9dpa | 266.8366924 | 257.1014675 | 261.96908 | -0.059554756 |
| homeostatic | 9dpa | 400.0577572 | 384.892383 | 392.4750701 | -0.059067268 |
| homeostatic | 9dpa | 30.70250191 | 27.20907382 | 28.95578787 | -0.17245642 |
| homeostatic | 9dpa | 36.91918757 | 47.25985608 | 42.08952182 | 0.348385498 |
| homeostatic | 9dpa | 44.30308954 | 38.54204978 | 41.42256966 | -0.205177535 |
| homeostatic | 9dpa | 55.54030179 | 49.00593974 | 52.27312076 | -0.18970498 |
| homeostatic | 9dpa | 55.46243152 | 83.76290708 | 69.6126693 | 0.594915563 |
| homeostatic | 9dpa | 11.17274359 | 37.07000118 | 24.12137238 | 1.730098671 |
| homeostatic | 9dpa | 245.9720365 | 262.8328506 | 254.4024436 | 0.089675404 |
| homeostatic | 9dpa | 8.79446782 | 29.24676129 | 19.02061455 | 1.731168775 |
| homeostatic | 9dpa | 243.382842 | 199.9490077 | 221.6659248 | -0.280592748 |

| | | | | | |
|---|---|---|---|---|---|
| homeostatic | 9dpa | 870.3635662 | 815.9087967 | 843.1361815 | -0.093147157 |
| homeostatic | 9dpa | 107.7749715 | 98.47098711 | 103.1229793 | -0.133129899 |
| homeostatic | 9dpa | 300.622875 | 264.6199213 | 282.6213982 | -0.187014299 |
| homeostatic | 9dpa | 27.64185043 | 40.49507804 | 34.06846424 | 0.549701727 |
| homeostatic | 9dpa | 27.90645942 | 45.00971842 | 36.45808892 | 0.688368107 |
| homeostatic | 9dpa | 36.65618922 | 43.52123872 | 40.08871397 | 0.254844308 |
| homeostatic | 9dpa | 162.0802989 | 143.6168089 | 152.8485539 | -0.177275175 |
| homeostatic | 9dpa | 107.4424885 | 195.4080822 | 151.4252853 | 0.863398255 |
| homeostatic | 9dpa | 50.07937384 | 46.38434406 | 48.23185895 | -0.131242782 |
| homeostatic | 9dpa | 109.4776136 | 60.50750898 | 84.9925613 | -0.856201616 |
| homeostatic | 9dpa | 34.54181067 | 19.18109664 | 26.86145365 | -0.848138819 |
| homeostatic | 9dpa | 54.67615903 | 60.42558597 | 57.5508725 | 0.128324231 |
| homeostatic | 9dpa | 34.26781153 | 41.12773966 | 37.6977756 | 0.263445855 |
| homeostatic | 9dpa | 18.02673125 | 47.47482536 | 32.75077831 | 1.397532762 |
| homeostatic | 9dpa | 152.3600525 | 135.5324628 | 143.9462577 | -0.171114099 |
| homeostatic | 9dpa | 37.4321983 | 32.1067914 | 34.76949485 | -0.231613578 |
| homeostatic | 9dpa | 21.47016054 | 37.56065354 | 29.51540704 | 0.809664889 |
| homeostatic | 9dpa | 21.47016054 | 37.56065354 | 29.51540704 | 0.809664889 |
| homeostatic | 9dpa | 41.78560562 | 15.8618262 | 28.82371591 | -1.393433941 |
| homeostatic | 9dpa | 46.84091547 | 74.00437991 | 60.42264769 | 0.660789962 |
| homeostatic | 9dpa | 137.7905926 | 89.98529734 | 113.887945 | -0.614973446 |
| homeostatic | 9dpa | 22.83788789 | 34.1686606 | 28.50327424 | 0.577918553 |
| homeostatic | 9dpa | 8.834262371 | 29.23696639 | 19.03561438 | 1.727619214 |
| homeostatic | 9dpa | 29.58109387 | 16.36456448 | 22.97282918 | -0.856602882 |
| homeostatic | 9dpa | 30.37212455 | 25.94651177 | 28.15931816 | -0.227023804 |
| homeostatic | 9dpa | 156.8644205 | 60.88683399 | 108.8756272 | -1.365380779 |
| homeostatic | 9dpa | 20.96851526 | 9.586418531 | 15.2774669 | -1.124028458 |
| homeostatic | 9dpa | 49.88258183 | 32.94280099 | 41.41269141 | -0.598154881 |
| homeostatic | 9dpa | 603.4225685 | 486.9302085 | 545.1763885 | -0.309632307 |
| homeostatic | 9dpa | 532.5608021 | 505.5919128 | 519.0763575 | -0.074881642 |
| homeostatic | 9dpa | 28.15471992 | 8.50469216 | 18.32970604 | -1.726640273 |
| homeostatic | 9dpa | 35.2978505 | 44.9237099 | 40.1107802 | 0.344398091 |
| homeostatic | 9dpa | 9.353924863 | 25.03736121 | 17.19564304 | 1.419851702 |
| homeostatic | 9dpa | 57.80953233 | 17.51282218 | 37.66117725 | -1.723147449 |
| homeostatic | 9dpa | 81.58099582 | 24.75345485 | 53.16722534 | -1.722130674 |
| homeostatic | 9dpa | 54.78645137 | 60.06817156 | 57.42731146 | 0.126414588 |
| homeostatic | 9dpa | 68.6945497 | 59.79838677 | 64.24646824 | -0.207520556 |
| homeostatic | 9dpa | 20.40878192 | 32.58775068 | 26.4982663 | 0.677059637 |
| homeostatic | 9dpa | 20.40878192 | 32.58775068 | 26.4982663 | 0.677059637 |
| homeostatic | 9dpa | 43.11598546 | 13.02339414 | 28.0696898 | -1.723734737 |
| homeostatic | 9dpa | 50.78335243 | 89.5103442 | 70.14684831 | 0.816781469 |
| homeostatic | 9dpa | 68.46748356 | 20.78067815 | 44.62408085 | -1.722011493 |
| homeostatic | 9dpa | 340.0583654 | 275.6343141 | 307.8463397 | -0.30189673 |
| homeostatic | 9dpa | 19.1533856 | 5.806365953 | 12.47987577 | -1.728762356 |
| homeostatic | 9dpa | 51.92728145 | 78.75465181 | 65.34096663 | 0.59935843 |

| | | | | | |
|---|---|---|---|---|---|
| homeostatic | 9dpa | 118.7071856 | 141.5167296 | 130.1119576 | 0.253351328 |
| homeostatic | 9dpa | 25.18135366 | 30.32711062 | 27.75423214 | 0.264607704 |
| homeostatic | 9dpa | 85.94764431 | 39.47390423 | 62.71077427 | -1.121237648 |
| homeostatic | 9dpa | 25.16851775 | 7.639955201 | 16.40423648 | -1.72523156 |
| homeostatic | 9dpa | 29.77970851 | 26.98063842 | 28.38017347 | -0.154314336 |
| homeostatic | 9dpa | 127.361857 | 121.224288 | 124.2930725 | -0.070858341 |
| homeostatic | 9dpa | 26.09550694 | 54.85619746 | 40.4758522 | 1.072023503 |
| homeostatic | 9dpa | 59.60011438 | 67.6710408 | 63.63557759 | 0.17926143 |
| homeostatic | 9dpa | 22.0598798 | 27.54858952 | 24.80423466 | 0.328457921 |
| homeostatic | 9dpa | 42.91514049 | 15.80335906 | 29.35924978 | -1.44325532 |
| homeostatic | 9dpa | 42.11331513 | 35.83197335 | 38.97264424 | -0.249378762 |
| homeostatic | 9dpa | 329.4013579 | 272.7816824 | 301.0915201 | -0.27363388 |
| homeostatic | 9dpa | 33.32697571 | 59.74201924 | 46.53449747 | 0.841822219 |
| homeostatic | 9dpa | 60.28349069 | 53.19980538 | 56.74164804 | -0.182348518 |
| homeostatic | 9dpa | 60.28349069 | 53.19980538 | 56.74164804 | -0.182348518 |
| homeostatic | 9dpa | 60.28349069 | 53.19980538 | 56.74164804 | -0.182348518 |
| homeostatic | 9dpa | 60.28349069 | 53.19980538 | 56.74164804 | -0.182348518 |
| homeostatic | 9dpa | 25.14492756 | 46.67901231 | 35.91196994 | 0.892785378 |
| homeostatic | 9dpa | 63.601427 | 54.44768161 | 59.02455431 | -0.231253089 |
| homeostatic | 9dpa | 224.4777174 | 406.7881781 | 315.6329477 | 0.85747804 |
| homeostatic | 9dpa | 239.113603 | 223.0634699 | 231.0885365 | -0.096882948 |
| homeostatic | 9dpa | 8.834262371 | 29.13927465 | 18.98676851 | 1.722781885 |
| homeostatic | 9dpa | 5424.390796 | 5802.350765 | 5613.37078 | 0.097359856 |
| homeostatic | 9dpa | 59.24481077 | 18.03029428 | 38.63755252 | -1.718525766 |
| homeostatic | 9dpa | 79.47392155 | 62.15712002 | 70.81552079 | -0.353814035 |
| homeostatic | 9dpa | 24.12109451 | 42.91088763 | 33.51599107 | 0.830249768 |
| homeostatic | 9dpa | 39.46995198 | 14.79721488 | 27.13358343 | -1.415935485 |
| homeostatic | 9dpa | 37.64491738 | 43.87409958 | 40.75950848 | 0.219805905 |
| homeostatic | 9dpa | 55.08186236 | 99.76268285 | 77.4222726 | 0.856348928 |
| homeostatic | 9dpa | 214.4500216 | 231.966707 | 223.2083643 | 0.11527814 |
| homeostatic | 9dpa | 71.32978268 | 75.82021913 | 73.57500091 | 0.098831348 |
| homeostatic | 9dpa | 668.9808072 | 705.3911907 | 687.1859989 | 0.075376015 |
| homeostatic | 9dpa | 508.7367576 | 479.0640457 | 493.9004016 | -0.08687787 |
| homeostatic | 9dpa | 49.69352212 | 54.72024301 | 52.20688256 | 0.143744907 |
| homeostatic | 9dpa | 44.51151135 | 16.75139513 | 30.63145324 | -1.410388009 |
| homeostatic | 9dpa | 105.9020626 | 68.75648988 | 87.32927624 | -0.622355878 |
| homeostatic | 9dpa | 1862.383781 | 1906.034452 | 1884.209117 | 0.035264327 |
| homeostatic | 9dpa | 45.07352823 | 13.70200404 | 29.38776613 | -1.717679306 |
| homeostatic | 9dpa | 101.3897086 | 96.38246287 | 98.88608572 | -0.085064013 |
| homeostatic | 9dpa | 798.8982592 | 750.1116491 | 774.5049541 | -0.092513915 |
| homeostatic | 9dpa | 318.5005769 | 361.7256313 | 340.1131041 | 0.183295443 |
| homeostatic | 9dpa | 49.33505917 | 60.53773128 | 54.93639523 | 0.29234835 |
| homeostatic | 9dpa | 47.0769307 | 70.72289577 | 58.89991324 | 0.58795438 |
| homeostatic | 9dpa | 55.0686972 | 20.83199923 | 37.95034821 | -1.402295685 |
| homeostatic | 9dpa | 95.85833371 | 63.69976059 | 79.77904715 | -0.591105379 |

| | | | | | |
| --- | --- | --- | --- | --- | --- |
| homeostatic | 9dpa | 26.27388494 | 46.3228376 | 36.29836127 | 0.818114407 |
| homeostatic | 9dpa | 120.2311109 | 177.846108 | 149.0386094 | 0.56491038 |
| homeostatic | 9dpa | 516.9975866 | 444.4591608 | 480.7283737 | -0.217927126 |
| homeostatic | 9dpa | 387.568669 | 339.6264998 | 363.5975844 | -0.191896896 |
| homeostatic | 9dpa | 81.42579391 | 24.80535213 | 53.11557302 | -1.714717453 |
| homeostatic | 9dpa | 42.86423759 | 20.17020244 | 31.51722001 | -1.087369799 |
| homeostatic | 9dpa | 437.4175598 | 449.9840564 | 443.7008081 | 0.044805503 |
| homeostatic | 9dpa | 53.07519513 | 19.83691794 | 36.45605653 | -1.419601097 |
| homeostatic | 9dpa | 24.11478503 | 29.89024379 | 27.00251441 | 0.319207734 |
| homeostatic | 9dpa | 32.15450445 | 35.85667986 | 34.00559215 | 0.164313176 |
| homeostatic | 9dpa | 46.43352126 | 53.33472593 | 49.8841236 | 0.185097441 |
| homeostatic | 9dpa | 11.40292418 | 19.83590599 | 15.61941509 | 0.795393143 |
| homeostatic | 9dpa | 44.50942537 | 66.91155581 | 55.71049059 | 0.585726495 |
| homeostatic | 9dpa | 67.67920671 | 46.29915367 | 56.98918019 | -0.544322973 |
| homeostatic | 9dpa | 67.67920671 | 46.29915367 | 56.98918019 | -0.544322973 |
| homeostatic | 9dpa | 67.67920671 | 46.29915367 | 56.98918019 | -0.544322973 |
| homeostatic | 9dpa | 57.31873081 | 73.44999758 | 65.38436419 | 0.359986987 |
| homeostatic | 9dpa | 36.72994054 | 44.58078231 | 40.65536142 | 0.270214702 |
| homeostatic | 9dpa | 31.93038148 | 9.684062309 | 20.8072219 | -1.716597029 |
| homeostatic | 9dpa | 66.53133697 | 85.7487758 | 76.14005638 | 0.365369428 |
| homeostatic | 9dpa | 327.7302154 | 309.4419046 | 318.58606 | -0.084507928 |
| homeostatic | 9dpa | 700.6278914 | 680.6181032 | 690.6229973 | -0.03978574 |
| homeostatic | 9dpa | 136.4215959 | 176.9501703 | 156.6858831 | 0.373568816 |
| homeostatic | 9dpa | 136.4215959 | 176.9501703 | 156.6858831 | 0.373568816 |
| homeostatic | 9dpa | 46.68200266 | 53.04775889 | 49.86488078 | 0.1934016 |
| homeostatic | 9dpa | 127.0401205 | 69.74174982 | 98.39093517 | -0.865551163 |
| homeostatic | 9dpa | 232.9741872 | 192.2293246 | 212.6017559 | -0.277967176 |
| homeostatic | 9dpa | 29.14326952 | 24.75474746 | 26.94900849 | -0.219996829 |
| homeostatic | 9dpa | 25.23265502 | 32.8075889 | 29.02012196 | 0.387209928 |
| homeostatic | 9dpa | 251.4111328 | 185.1953028 | 218.3032178 | -0.44055621 |
| homeostatic | 9dpa | 35.76697897 | 13.58649943 | 24.6767392 | -1.394232946 |
| homeostatic | 9dpa | 19.02492398 | 27.9751983 | 23.50006114 | 0.558354418 |
| homeostatic | 9dpa | 48.90789175 | 86.9008316 | 67.90436167 | 0.830330283 |
| homeostatic | 9dpa | 175.3975975 | 263.8098259 | 219.6037117 | 0.588796944 |
| homeostatic | 9dpa | 64.47218673 | 55.30592295 | 59.88905484 | -0.224367449 |
| homeostatic | 9dpa | 16.10953726 | 52.77014098 | 34.43983912 | 1.712084764 |
| homeostatic | 9dpa | 8.398985388 | 18.1466023 | 13.27279384 | 1.113224979 |
| homeostatic | 9dpa | 26.26220223 | 14.67085633 | 20.46652928 | -0.845722942 |
| homeostatic | 9dpa | 26.26220223 | 14.67085633 | 20.46652928 | -0.845722942 |
| homeostatic | 9dpa | 20.06942656 | 65.74223144 | 42.905829 | 1.710950613 |
| homeostatic | 9dpa | 41.68480877 | 36.09264166 | 38.88872521 | -0.219218983 |
| homeostatic | 9dpa | 41.62558948 | 62.01149784 | 51.81854366 | 0.578060111 |
| homeostatic | 9dpa | 229.9684298 | 112.7453267 | 171.3568782 | -1.028203081 |
| homeostatic | 9dpa | 30.60347388 | 83.60464594 | 57.10405991 | 1.44878249 |
| homeostatic | 9dpa | 12.40245462 | 40.67424767 | 26.53835114 | 1.712425199 |

| | | | | | |
|---|---|---|---|---|---|
| homeostatic | 9dpa | 226.9131867 | 245.9258953 | 236.419541 | 0.113964195 |
| homeostatic | 9dpa | 43.45294854 | 16.52969256 | 29.99132055 | -1.390304246 |
| homeostatic | 9dpa | 3607.820186 | 2683.141672 | 3145.480929 | -0.427320486 |
| homeostatic | 9dpa | 2102.270004 | 2034.533797 | 2068.4019 | -0.045829279 |
| homeostatic | 9dpa | 30.90499543 | 17.71288512 | 24.30894028 | -0.802178059 |
| homeostatic | 9dpa | 208.4091878 | 196.988501 | 202.6988444 | -0.078361247 |
| homeostatic | 9dpa | 48.40804743 | 85.7589004 | 67.08347392 | 0.826013693 |
| homeostatic | 9dpa | 41.26461508 | 62.62900402 | 51.94680955 | 0.600756311 |
| homeostatic | 9dpa | 55.27867893 | 61.97989808 | 58.62928851 | 0.151048239 |
| homeostatic | 9dpa | 407.5419463 | 423.6414543 | 415.5917003 | 0.059760627 |
| homeostatic | 9dpa | 77.14736207 | 58.68668637 | 67.91702422 | -0.393701154 |
| homeostatic | 9dpa | 12.44346978 | 22.07030082 | 17.2568853 | 0.82588544 |
| homeostatic | 9dpa | 11.19693176 | 30.01139375 | 20.60416275 | 1.420542618 |
| homeostatic | 9dpa | 26.10836115 | 47.36156948 | 36.73496532 | 0.858829498 |
| homeostatic | 9dpa | 769.4451546 | 686.1268897 | 727.7860221 | -0.165069482 |
| homeostatic | 9dpa | 40.92145715 | 15.46045525 | 28.1909562 | -1.402475414 |
| homeostatic | 9dpa | 210.2157307 | 229.0486383 | 219.6321845 | 0.123522006 |
| homeostatic | 9dpa | 39.8377219 | 27.17020879 | 33.50396535 | -0.547901643 |
| homeostatic | 9dpa | 47.24796407 | 14.46711397 | 30.85753902 | -1.70778551 |
| homeostatic | 9dpa | 213.1049785 | 223.0227594 | 218.063869 | 0.058252511 |
| homeostatic | 9dpa | 79.9195246 | 84.44191754 | 82.18072107 | 0.084215142 |
| homeostatic | 9dpa | 44.41400829 | 66.5792799 | 55.49664409 | 0.582251788 |
| homeostatic | 9dpa | 71.8077305 | 91.81296088 | 81.81034569 | 0.354935635 |
| homeostatic | 9dpa | 37.31140305 | 11.42140577 | 24.36640441 | -1.708408977 |
| homeostatic | 9dpa | 5603.162172 | 5249.067391 | 5426.114782 | -0.094447529 |
| homeostatic | 9dpa | 695.8927947 | 737.2954071 | 716.5941009 | 0.084527953 |
| homeostatic | 9dpa | 109.126574 | 99.27809519 | 104.2023346 | -0.146134244 |
| homeostatic | 9dpa | 139.3386354 | 42.78374913 | 91.06119225 | -1.704307383 |
| homeostatic | 9dpa | 109.1006192 | 40.43794723 | 74.76928319 | -1.432200583 |
| homeostatic | 9dpa | 106.5980456 | 117.6944437 | 112.1462446 | 0.147639765 |
| homeostatic | 9dpa | 43.30839378 | 141.1186811 | 92.21353744 | 1.704025271 |
| homeostatic | 9dpa | 68.63374215 | 125.3810479 | 97.00739504 | 0.868900899 |
| homeostatic | 9dpa | 18.69009109 | 5.676864112 | 12.1834776 | -1.711923649 |
| homeostatic | 9dpa | 15.84970602 | 41.24923023 | 28.54946812 | 1.379661056 |
| homeostatic | 9dpa | 118.9373309 | 126.6087765 | 122.7730537 | 0.098460368 |
| homeostatic | 9dpa | 429.6535454 | 446.0029265 | 437.828236 | 0.05874888 |
| homeostatic | 9dpa | 43.31618779 | 32.57541061 | 37.9457992 | -0.405452298 |
| homeostatic | 9dpa | 1482.706001 | 1422.650533 | 1452.678267 | -0.05937914 |
| homeostatic | 9dpa | 85.46566745 | 105.32004 | 95.39285373 | 0.302777522 |
| homeostatic | 9dpa | 22.0365069 | 46.92386811 | 34.4801875 | 1.091956069 |
| homeostatic | 9dpa | 55.63857067 | 83.81523323 | 69.72690195 | 0.589422143 |
| homeostatic | 9dpa | 2263.859375 | 2115.825721 | 2189.842548 | -0.096877416 |
| homeostatic | 9dpa | 14.97667523 | 33.43623351 | 24.20645437 | 1.156664575 |
| homeostatic | 9dpa | 85.12119796 | 66.28185196 | 75.70152496 | -0.364848682 |
| homeostatic | 9dpa | 100.1314692 | 94.34062482 | 97.23604703 | -0.096522254 |

| | | | | | |
|---|---|---|---|---|---|
| homeostatic | 9dpa | 323.7667891 | 306.3605943 | 315.0636917 | -0.084072216 |
| homeostatic | 9dpa | 753.0594737 | 705.0321284 | 729.045801 | -0.094522447 |
| homeostatic | 9dpa | 77.4811309 | 50.94714351 | 64.2141372 | -0.602460262 |
| homeostatic | 9dpa | 15.50709708 | 23.41681355 | 19.46195531 | 0.587021183 |
| homeostatic | 9dpa | 63.64469903 | 43.31335703 | 53.47902803 | -0.554304872 |
| homeostatic | 9dpa | 24.69482825 | 7.559726365 | 16.12727731 | -1.707212042 |
| homeostatic | 9dpa | 82.56960293 | 45.78766407 | 64.1786335 | -0.851631126 |
| homeostatic | 9dpa | 33.78823383 | 10.39033907 | 22.08928645 | -1.704764479 |
| homeostatic | 9dpa | 171.277234 | 208.3187158 | 189.7979749 | 0.280139657 |
| homeostatic | 9dpa | 42.64759766 | 37.25116787 | 39.94938276 | -0.184000433 |
| homeostatic | 9dpa | 20.18475173 | 42.37111141 | 31.27793157 | 1.07044393 |
| homeostatic | 9dpa | 716.5676725 | 665.0893057 | 690.8284891 | -0.108900008 |
| homeostatic | 9dpa | 45.06379507 | 53.58247884 | 49.32313695 | 0.24462086 |
| homeostatic | 9dpa | 32.85111934 | 57.14286848 | 44.99699391 | 0.799162163 |
| homeostatic | 9dpa | 22.75803239 | 18.58235362 | 20.670193 | -0.312443965 |
| homeostatic | 9dpa | 121.7196258 | 67.01883717 | 94.36923151 | -0.860089145 |
| homeostatic | 9dpa | 233.5603097 | 145.0226071 | 189.2914584 | -0.688510617 |
| homeostatic | 9dpa | 136.9529929 | 85.16763921 | 111.060316 | -0.685705674 |
| homeostatic | 9dpa | 16.64005962 | 43.28354905 | 29.96180433 | 1.379710261 |
| homeostatic | 9dpa | 74.72095859 | 68.67108687 | 71.69602273 | -0.112975293 |
| homeostatic | 9dpa | 11.94823989 | 31.51413025 | 21.73118507 | 1.401705376 |
| homeostatic | 9dpa | 37.0446132 | 41.12899338 | 39.08680329 | 0.149803271 |
| homeostatic | 9dpa | 13.86671635 | 36.18677748 | 25.02674691 | 1.384507949 |
| homeostatic | 9dpa | 20.44458298 | 54.41169733 | 37.42814015 | 1.411755081 |
| homeostatic | 9dpa | 307.5435669 | 274.3561832 | 290.9498751 | -0.166735507 |
| homeostatic | 9dpa | 71.17702086 | 39.42329946 | 55.30016016 | -0.853504632 |
| homeostatic | 9dpa | 90.05711709 | 110.914251 | 100.485684 | 0.304953136 |
| homeostatic | 9dpa | 356.8388158 | 299.1030631 | 327.9709394 | -0.257215646 |
| homeostatic | 9dpa | 24.56068437 | 7.513496619 | 16.03709049 | -1.703594408 |
| homeostatic | 9dpa | 284.3664126 | 303.7243915 | 294.0454021 | 0.098338161 |
| homeostatic | 9dpa | 32.71250393 | 28.82132008 | 30.766912 | -0.16534394 |
| homeostatic | 9dpa | 257.6153553 | 248.1238641 | 252.8696097 | -0.056079008 |
| homeostatic | 9dpa | 34.29652804 | 25.16820843 | 29.73236823 | -0.439989024 |
| homeostatic | 9dpa | 73.97401803 | 84.93636271 | 79.45519037 | 0.199277547 |
| homeostatic | 9dpa | 40.21221765 | 52.64595931 | 46.42908848 | 0.387897893 |
| homeostatic | 9dpa | 62.23528961 | 54.45799904 | 58.34664432 | -0.202788219 |
| homeostatic | 9dpa | 1847.193522 | 1771.970156 | 1809.581839 | -0.058803022 |
| homeostatic | 9dpa | 183.7148916 | 216.894029 | 200.3044603 | 0.240712483 |
| homeostatic | 9dpa | 4920.770425 | 5147.81788 | 5034.294153 | 0.06536818 |
| homeostatic | 9dpa | 28.05631211 | 59.09426652 | 43.57528932 | 1.073976229 |
| homeostatic | 9dpa | 33.98986134 | 25.03777284 | 29.51381709 | -0.443404418 |
| homeostatic | 9dpa | 62.37361655 | 51.91470161 | 57.14415908 | -0.255105692 |
| homeostatic | 9dpa | 26.5469025 | 21.37188853 | 23.95939552 | -0.306015525 |
| homeostatic | 9dpa | 46.55406453 | 38.58771056 | 42.57088755 | -0.276034502 |
| homeostatic | 9dpa | 252.0175219 | 285.5397347 | 268.7786283 | 0.180483292 |

| | | | | | |
|---|---|---|---|---|---|
| homeostatic | 9dpa | 17.63011558 | 25.03863445 | 21.33437502 | 0.503901355 |
| homeostatic | 9dpa | 20.67212303 | 43.75742305 | 32.21477304 | 1.082703624 |
| homeostatic | 9dpa | 25.54289818 | 54.31945939 | 39.93117879 | 1.088869169 |
| homeostatic | 9dpa | 164.1870927 | 142.3599115 | 153.2735021 | -0.208042395 |
| homeostatic | 9dpa | 36.98564323 | 32.55861552 | 34.77212937 | -0.200405363 |
| homeostatic | 9dpa | 9.706701443 | 31.4964569 | 20.60157917 | 1.699401211 |
| homeostatic | 9dpa | 385.3576947 | 371.4180792 | 378.387887 | -0.059289537 |
| homeostatic | 9dpa | 391.6470541 | 410.1772533 | 400.9121537 | 0.070547118 |
| homeostatic | 9dpa | 36.75308801 | 41.38721269 | 39.07015035 | 0.16378115 |
| homeostatic | 9dpa | 30.59525152 | 17.24348343 | 23.91936747 | -0.829960911 |
| homeostatic | 9dpa | 18.05662068 | 31.40401977 | 24.73032023 | 0.79861374 |
| homeostatic | 9dpa | 228.6766204 | 212.9786798 | 220.8276501 | -0.101914648 |
| homeostatic | 9dpa | 13.91068526 | 45.07723115 | 29.4939582 | 1.696917367 |
| homeostatic | 9dpa | 69.05616357 | 73.81055698 | 71.43336028 | 0.105577511 |
| homeostatic | 9dpa | 205.67622 | 178.7627602 | 192.2194901 | -0.20535573 |
| homeostatic | 9dpa | 57.09034795 | 71.28191702 | 64.18613249 | 0.318409353 |
| homeostatic | 9dpa | 81.89889367 | 55.91234381 | 68.90561874 | -0.548640853 |
| homeostatic | 9dpa | 27.76571777 | 31.78087461 | 29.77329619 | 0.179824151 |
| homeostatic | 9dpa | 647.85776 | 672.9629154 | 660.4103377 | 0.054183274 |
| homeostatic | 9dpa | 34.77422271 | 28.82170399 | 31.79796335 | -0.283760491 |
| homeostatic | 9dpa | 2811.082849 | 2692.4992 | 2751.791025 | -0.061567503 |
| homeostatic | 9dpa | 28.18739686 | 59.77498021 | 43.98118853 | 1.082251012 |
| homeostatic | 9dpa | 40.4197745 | 44.96868703 | 42.69423077 | 0.158029714 |
| homeostatic | 9dpa | 38.64237056 | 11.9290238 | 25.28569718 | -1.696162433 |
| homeostatic | 9dpa | 273.8840697 | 293.5683206 | 283.7261951 | 0.098363657 |
| homeostatic | 9dpa | 33.78593951 | 27.8923087 | 30.83912411 | -0.278334761 |
| homeostatic | 9dpa | 48.80338216 | 62.22880781 | 55.51609499 | 0.353221553 |
| homeostatic | 9dpa | 79.38558871 | 64.92030908 | 72.15294889 | -0.283121531 |
| homeostatic | 9dpa | 3434.104891 | 3332.733384 | 3383.419138 | -0.042283795 |
| homeostatic | 9dpa | 30.77096077 | 27.52974476 | 29.15035277 | -0.161519707 |
| homeostatic | 9dpa | 185.9961169 | 157.7679094 | 171.8820131 | -0.24066698 |
| homeostatic | 9dpa | 59.23214072 | 33.15184461 | 46.19199267 | -0.834012486 |
| homeostatic | 9dpa | 369.1045932 | 398.6361719 | 383.8703825 | 0.113257076 |
| homeostatic | 9dpa | 111.5573327 | 42.38242297 | 76.96987783 | -1.396531719 |
| homeostatic | 9dpa | 53.3571689 | 34.01721696 | 43.68719293 | -0.646439739 |
| homeostatic | 9dpa | 134.5896027 | 103.7167338 | 119.1531682 | -0.375961546 |
| homeostatic | 9dpa | 76.23544908 | 84.6136281 | 80.42453859 | 0.152840196 |
| homeostatic | 9dpa | 93.08527031 | 106.9319134 | 100.0085919 | 0.203016777 |
| homeostatic | 9dpa | 152.4513806 | 206.4460648 | 179.4487227 | 0.436439338 |
| homeostatic | 9dpa | 414.7984053 | 400.3952507 | 407.596828 | -0.049945028 |
| homeostatic | 9dpa | 69.98712965 | 105.4886293 | 87.73787948 | 0.593859209 |
| homeostatic | 9dpa | 67.53409054 | 44.7483733 | 56.14123192 | -0.593640957 |
| homeostatic | 9dpa | 86.69997212 | 70.59203996 | 78.64600604 | -0.296504983 |
| homeostatic | 9dpa | 86.69997212 | 70.59203996 | 78.64600604 | -0.296504983 |
| homeostatic | 9dpa | 107.9572328 | 71.23956647 | 89.59839962 | -0.599908338 |

| | | | | | |
|---|---|---|---|---|---|
| homeostatic | 9dpa | 28.88140594 | 38.09791233 | 33.48965914 | 0.398595012 |
| homeostatic | 9dpa | 440.6577265 | 487.1443509 | 463.9010387 | 0.14561657 |
| homeostatic | 9dpa | 92.90172043 | 35.27945338 | 64.0905869 | -1.397152562 |
| homeostatic | 9dpa | 34.19346489 | 30.44747079 | 32.32046784 | -0.191695428 |
| homeostatic | 9dpa | 34.19346489 | 30.44747079 | 32.32046784 | -0.191695428 |
| homeostatic | 9dpa | 34.19346489 | 30.44747079 | 32.32046784 | -0.191695428 |
| homeostatic | 9dpa | 34.19346489 | 30.44747079 | 32.32046784 | -0.191695428 |
| homeostatic | 9dpa | 44.53630701 | 50.07055277 | 47.30342989 | 0.176835034 |
| homeostatic | 9dpa | 76.66531279 | 69.35975093 | 73.01253186 | -0.139212009 |
| homeostatic | 9dpa | 24.97735065 | 7.680463211 | 16.32890693 | -1.696283938 |
| homeostatic | 9dpa | 80.6998233 | 73.30890962 | 77.00436646 | -0.136891452 |
| homeostatic | 9dpa | 106.9043002 | 126.436496 | 116.6703981 | 0.236785955 |
| homeostatic | 9dpa | 69.64914359 | 56.57272173 | 63.11093266 | -0.294569442 |
| homeostatic | 9dpa | 76.18656091 | 90.99438492 | 83.59047291 | 0.257309778 |
| homeostatic | 9dpa | 66.73123874 | 61.82880047 | 64.28001961 | -0.104939287 |
| homeostatic | 9dpa | 532.5708615 | 555.2474742 | 543.9091678 | 0.057651976 |
| homeostatic | 9dpa | 43.26326096 | 39.88804804 | 41.5756545 | -0.121460775 |
| homeostatic | 9dpa | 35.78365455 | 30.19236434 | 32.98800945 | -0.237008353 |
| homeostatic | 9dpa | 21.42914868 | 38.35143941 | 29.89029404 | 0.838068975 |
| homeostatic | 9dpa | 236.2626033 | 280.3589559 | 258.3107796 | 0.245156422 |
| homeostatic | 9dpa | 11.69240608 | 37.79639887 | 24.74440247 | 1.692909741 |
| homeostatic | 9dpa | 487.2494053 | 551.7600032 | 519.5047042 | 0.179761951 |
| homeostatic | 9dpa | 65.74049363 | 101.6513205 | 83.69590705 | 0.631071323 |
| homeostatic | 9dpa | 1927.278692 | 1839.532864 | 1883.405778 | -0.066182492 |
| homeostatic | 9dpa | 39.67680559 | 32.88934022 | 36.28307291 | -0.267093633 |
| homeostatic | 9dpa | 27.10117395 | 8.348329577 | 17.72475176 | -1.693915546 |
| homeostatic | 9dpa | 468.8445102 | 491.304087 | 480.0742986 | 0.063898477 |
| homeostatic | 9dpa | 28.81006976 | 35.07469388 | 31.94238182 | 0.275140866 |
| homeostatic | 9dpa | 65.72711914 | 36.97739347 | 51.3522563 | -0.82838188 |
| homeostatic | 9dpa | 120.6111945 | 138.6753745 | 129.6432845 | 0.201672173 |
| homeostatic | 9dpa | 49.14181794 | 15.22854103 | 32.18517948 | -1.690470089 |
| homeostatic | 9dpa | 29.31695409 | 22.55846936 | 25.93771173 | -0.385687691 |
| homeostatic | 9dpa | 16.64005962 | 53.65150681 | 35.14578321 | 1.68989024 |
| homeostatic | 9dpa | 62.20244602 | 92.18878597 | 77.19561599 | 0.568296731 |
| homeostatic | 9dpa | 367.0040799 | 343.3211095 | 355.1625947 | -0.098501411 |
| homeostatic | 9dpa | 112.5600221 | 93.23300584 | 102.896514 | -0.271750502 |
| homeostatic | 9dpa | 37.50096465 | 21.39137368 | 29.44616916 | -0.8080949 |
| homeostatic | 9dpa | 6435.283464 | 6600.420946 | 6517.852205 | 0.037146426 |
| homeostatic | 9dpa | 601.0308127 | 585.8884205 | 593.4596166 | -0.034852758 |
| homeostatic | 9dpa | 130.8462435 | 71.90480588 | 101.3755247 | -0.862999121 |
| homeostatic | 9dpa | 742.62915 | 710.1237064 | 726.3764282 | -0.063692003 |
| homeostatic | 9dpa | 29.05413807 | 22.79948478 | 25.92681143 | -0.35221737 |
| homeostatic | 9dpa | 484.993743 | 500.8391018 | 492.9164224 | 0.044393755 |
| homeostatic | 9dpa | 240.8922483 | 231.1952451 | 236.0437467 | -0.056387541 |
| homeostatic | 9dpa | 29.39844037 | 25.03754666 | 27.21799351 | -0.217916892 |

| | | | | | |
|---|---|---|---|---|---|
| homeostatic | 9dpa | 255.5671331 | 213.5400704 | 234.5536018 | -0.258637082 |
| homeostatic | 9dpa | 63.94146328 | 72.53748582 | 68.23947455 | 0.177323238 |
| homeostatic | 9dpa | 45.16396464 | 17.15896992 | 31.16146728 | -1.397461344 |
| homeostatic | 9dpa | 75.83784234 | 112.2821383 | 94.05999031 | 0.566350207 |
| homeostatic | 9dpa | 184.8535198 | 195.603404 | 190.2284619 | 0.079246238 |
| homeostatic | 9dpa | 14.43194719 | 46.55324645 | 30.49259682 | 1.688428649 |
| homeostatic | 9dpa | 345.6362919 | 335.157167 | 340.3967294 | -0.046415499 |
| homeostatic | 9dpa | 43.45153365 | 80.12479621 | 61.78816493 | 0.881088138 |
| homeostatic | 9dpa | 84.30669699 | 60.9805744 | 72.6436357 | -0.465797466 |
| homeostatic | 9dpa | 43.77750536 | 39.65480331 | 41.71615433 | -0.148451327 |
| homeostatic | 9dpa | 26.04881148 | 12.31571316 | 19.18226232 | -1.07484872 |
| homeostatic | 9dpa | 2472.344035 | 2317.065123 | 2394.704579 | -0.094200066 |
| homeostatic | 9dpa | 40.4033316 | 19.08579295 | 29.74456227 | -1.08010759 |
| homeostatic | 9dpa | 43.37263236 | 55.65182607 | 49.51222922 | 0.354010289 |
| homeostatic | 9dpa | 95.69322773 | 119.9025957 | 107.7979117 | 0.324839748 |
| homeostatic | 9dpa | 148.7299532 | 168.8766711 | 158.8033122 | 0.180776456 |
| homeostatic | 9dpa | 206.7267207 | 180.1013745 | 193.4140476 | -0.19895621 |
| homeostatic | 9dpa | 19.84392739 | 51.08851396 | 35.46622067 | 1.36241299 |
| homeostatic | 9dpa | 22.7683376 | 27.00414965 | 24.88624363 | 0.257013803 |
| homeostatic | 9dpa | 263.1941372 | 213.5288385 | 238.3614879 | -0.303477999 |
| homeostatic | 9dpa | 3644.303094 | 3999.392144 | 3821.847619 | 0.13394004 |
| homeostatic | 9dpa | 47.30855932 | 82.85581949 | 65.08218941 | 0.809071418 |
| homeostatic | 9dpa | 99.63697272 | 120.7405899 | 110.1887813 | 0.275809691 |
| homeostatic | 9dpa | 126.2660804 | 119.5275492 | 122.8968148 | -0.08760519 |
| homeostatic | 9dpa | 53.51879055 | 47.42054021 | 50.46966538 | -0.162778164 |
| homeostatic | 9dpa | 53.08414804 | 48.77799787 | 50.93107295 | -0.137369403 |
| homeostatic | 9dpa | 17.86074155 | 8.032209262 | 12.94647541 | -1.152234651 |
| homeostatic | 9dpa | 67.31245158 | 62.83634988 | 65.07440073 | -0.102903502 |
| homeostatic | 9dpa | 216.8015199 | 172.1346079 | 194.4680639 | -0.331431685 |
| homeostatic | 9dpa | 59.34015709 | 48.80914229 | 54.07464969 | -0.290972309 |
| homeostatic | 9dpa | 91.73128485 | 28.55128715 | 60.141286 | -1.682525772 |
| homeostatic | 9dpa | 15.80805664 | 41.82032814 | 28.81419239 | 1.4036776 |
| homeostatic | 9dpa | 28.23945149 | 23.37857673 | 25.80901411 | -0.270018172 |
| homeostatic | 9dpa | 433.3928113 | 415.3358749 | 424.3643431 | -0.057697787 |
| homeostatic | 9dpa | 13.27558173 | 27.31189414 | 20.29373793 | 1.040270201 |
| homeostatic | 9dpa | 65.57411806 | 82.40970553 | 73.99191179 | 0.326715155 |
| homeostatic | 9dpa | 400.4603238 | 426.9048189 | 413.6825713 | 0.088405737 |
| homeostatic | 9dpa | 48.91471689 | 32.06422972 | 40.48947331 | -0.611635947 |
| homeostatic | 9dpa | 335.8594234 | 353.8429171 | 344.8511702 | 0.070084855 |
| homeostatic | 9dpa | 46.12719485 | 97.79665156 | 71.9619232 | 1.084763493 |
| homeostatic | 9dpa | 46.12719485 | 97.79665156 | 71.9619232 | 1.084763493 |
| homeostatic | 9dpa | 40.94625755 | 19.33064205 | 30.1384498 | -1.082756271 |
| homeostatic | 9dpa | 34.64665731 | 16.06795319 | 25.35730525 | -1.106596094 |
| homeostatic | 9dpa | 40.41855719 | 26.77311616 | 33.59583668 | -0.59678869 |
| homeostatic | 9dpa | 36.72121505 | 65.29135524 | 51.00628514 | 0.828881732 |

| | | | | | |
|---|---|---|---|---|---|
| homeostatic | 9dpa | 69.15834104 | 76.66269363 | 72.91051734 | 0.135860092 |
| homeostatic | 9dpa | 73.64952233 | 41.13000234 | 57.38976233 | -0.840480071 |
| homeostatic | 9dpa | 188.5688787 | 197.2030107 | 192.8859447 | 0.074321936 |
| homeostatic | 9dpa | 807.0234919 | 882.8544676 | 844.9389798 | 0.13108026 |
| homeostatic | 9dpa | 24.10550626 | 28.45716788 | 26.28133707 | 0.22577854 |
| homeostatic | 9dpa | 29.45042918 | 16.25918791 | 22.85480854 | -0.860609213 |
| homeostatic | 9dpa | 163.4925773 | 141.6510464 | 152.5718119 | -0.20599067 |
| homeostatic | 9dpa | 320.5447765 | 356.4074745 | 338.4761255 | 0.154341284 |
| homeostatic | 9dpa | 33.92821032 | 19.40375036 | 26.66598034 | -0.80414445 |
| homeostatic | 9dpa | 236.1965484 | 203.7854726 | 219.9910105 | -0.215589921 |
| homeostatic | 9dpa | 63.49505704 | 51.91017765 | 57.70261734 | -0.291167856 |
| homeostatic | 9dpa | 33.57329685 | 72.0630017 | 52.81814927 | 1.101231738 |
| homeostatic | 9dpa | 253.9737383 | 268.4291949 | 261.2014666 | 0.074884662 |
| homeostatic | 9dpa | 31.7749266 | 9.898551667 | 20.83673913 | -1.683174154 |
| homeostatic | 9dpa | 13.76219969 | 20.59059824 | 17.17639897 | 0.578956648 |
| homeostatic | 9dpa | 59.51042094 | 53.06884783 | 56.28963439 | -0.174447488 |
| homeostatic | 9dpa | 98.75851693 | 54.65644859 | 76.70748276 | -0.854868386 |
| homeostatic | 9dpa | 106.9627076 | 50.11414213 | 78.53842485 | -1.093851394 |
| homeostatic | 9dpa | 102.6174557 | 83.18894642 | 92.90320104 | -0.298316034 |
| homeostatic | 9dpa | 127.3056925 | 109.6658859 | 118.4857892 | -0.216164543 |
| homeostatic | 9dpa | 38.45181891 | 14.88321128 | 26.66751509 | -1.36912618 |
| homeostatic | 9dpa | 82.1287762 | 77.34361048 | 79.73619334 | -0.094998807 |
| homeostatic | 9dpa | 44.37204587 | 38.59907293 | 41.4855594 | -0.18507556 |
| homeostatic | 9dpa | 1436.239012 | 1350.937542 | 1393.588277 | -0.087697607 |
| homeostatic | 9dpa | 2793.855544 | 2862.476117 | 2828.16583 | 0.035531606 |
| homeostatic | 9dpa | 32.243474 | 15.23418496 | 23.73882948 | -1.08179285 |
| homeostatic | 9dpa | 232.8641838 | 197.4515106 | 215.1578472 | -0.234891699 |
| homeostatic | 9dpa | 32.74263739 | 10.18496208 | 21.46379973 | -1.680895035 |
| homeostatic | 9dpa | 26.97719257 | 10.33241823 | 18.6548054 | -1.381719289 |
| homeostatic | 9dpa | 1105.302226 | 1029.864052 | 1067.583139 | -0.10335826 |
| homeostatic | 9dpa | 179.5233986 | 197.0742554 | 188.298827 | 0.136623864 |
| homeostatic | 9dpa | 33.2469712 | 39.43007544 | 36.33852332 | 0.251649715 |
| homeostatic | 9dpa | 39.49159079 | 43.85041053 | 41.67100066 | 0.164307542 |
| homeostatic | 9dpa | 19.60050684 | 43.87927529 | 31.73989107 | 1.161802432 |
| homeostatic | 9dpa | 43.60578154 | 48.07926633 | 45.84252394 | 0.130948968 |
| homeostatic | 9dpa | 24.34862496 | 13.40246022 | 18.87554259 | -0.861336855 |
| homeostatic | 9dpa | 142.6127902 | 153.2612337 | 147.937012 | 0.107313061 |
| homeostatic | 9dpa | 321.3608343 | 331.8987881 | 326.6298112 | 0.054131789 |
| homeostatic | 9dpa | 39.56440361 | 18.70397357 | 29.13418859 | -1.083163766 |
| homeostatic | 9dpa | 18.55300442 | 5.806365953 | 12.17968518 | -1.682531591 |
| homeostatic | 9dpa | 65.13469098 | 77.98624072 | 71.56046585 | 0.265907303 |
| homeostatic | 9dpa | 184.3899002 | 214.523427 | 199.4566636 | 0.215327048 |
| homeostatic | 9dpa | 255.7314296 | 263.6422244 | 259.686827 | 0.04380693 |
| homeostatic | 9dpa | 14.74532637 | 38.00870998 | 26.37701818 | 1.367558374 |
| homeostatic | 9dpa | 123.788703 | 97.2276565 | 110.5081797 | -0.348645591 |

| | | | | | |
|---|---|---|---|---|---|
| homeostatic | 9dpa | 105.9250616 | 91.09264856 | 98.5088551 | -0.221673589 |
| homeostatic | 9dpa | 321.256806 | 523.2982828 | 422.2775444 | 0.703796634 |
| homeostatic | 9dpa | 56.0643899 | 17.53149211 | 36.79794101 | -1.675032406 |
| homeostatic | 9dpa | 110.0068311 | 62.40898613 | 86.20790863 | -0.816852011 |
| homeostatic | 9dpa | 50.25981284 | 72.39500463 | 61.32740873 | 0.526054869 |
| homeostatic | 9dpa | 188.00552 | 203.002886 | 195.504203 | 0.108149626 |
| homeostatic | 9dpa | 53.04101035 | 43.16020121 | 48.10060578 | -0.291923464 |
| homeostatic | 9dpa | 507.4408161 | 491.0414723 | 499.2411442 | -0.048913824 |
| homeostatic | 9dpa | 53.12414294 | 92.78292641 | 72.95353468 | 0.804557192 |
| homeostatic | 9dpa | 274.3786999 | 283.5197936 | 278.9492468 | 0.053738488 |
| homeostatic | 9dpa | 43.60119885 | 34.78345011 | 39.19232448 | -0.336798022 |
| homeostatic | 9dpa | 11.92537606 | 25.53260633 | 18.72899119 | 1.101880257 |
| homeostatic | 9dpa | 22.79788081 | 29.65250945 | 26.22519513 | 0.384148823 |
| homeostatic | 9dpa | 24.2616672 | 17.09588001 | 20.67877361 | -0.502871342 |
| homeostatic | 9dpa | 56.33990519 | 83.1429901 | 69.74144764 | 0.562315374 |
| homeostatic | 9dpa | 25.31225843 | 29.35398412 | 27.33312128 | 0.200280457 |
| homeostatic | 9dpa | 61.52430707 | 110.9953982 | 86.25985266 | 0.851560131 |
| homeostatic | 9dpa | 30.18801984 | 9.47354445 | 19.83078215 | -1.676406845 |
| homeostatic | 9dpa | 559.9184943 | 546.7496072 | 553.3340507 | -0.039345913 |
| homeostatic | 9dpa | 32.73460678 | 45.25441524 | 38.99451101 | 0.462541854 |
| homeostatic | 9dpa | 33.96246556 | 39.38775694 | 36.67511125 | 0.196311067 |
| homeostatic | 9dpa | 86.93581402 | 49.67859337 | 68.3072037 | -0.806179316 |
| homeostatic | 9dpa | 657.0858239 | 633.9402182 | 645.5130211 | -0.051878941 |
| homeostatic | 9dpa | 414.8113049 | 382.6626615 | 398.7369832 | -0.113605443 |
| homeostatic | 9dpa | 96.02723063 | 79.97214694 | 87.99968879 | -0.265494027 |
| homeostatic | 9dpa | 57.12095969 | 22.25278642 | 39.68687306 | -1.358290707 |
| homeostatic | 9dpa | 363.5760997 | 415.0933904 | 389.334745 | 0.191950556 |
| homeostatic | 9dpa | 126.9302465 | 132.9036173 | 129.9169319 | 0.065384347 |
| homeostatic | 9dpa | 44.18053318 | 40.14176468 | 42.16114893 | -0.134116119 |
| homeostatic | 9dpa | 31.57425636 | 9.898551667 | 20.73640401 | -1.674001359 |
| homeostatic | 9dpa | 109.2874395 | 84.2873089 | 96.78737418 | -0.375544573 |
| homeostatic | 9dpa | 43.45232808 | 17.03059234 | 30.24146021 | -1.347651663 |
| homeostatic | 9dpa | 28.85999402 | 9.016195943 | 18.93809498 | -1.674156208 |
| homeostatic | 9dpa | 346.744684 | 327.41454 | 337.079612 | -0.083456033 |
| homeostatic | 9dpa | 154.1992348 | 136.5248136 | 145.3620242 | -0.175578085 |
| homeostatic | 9dpa | 250.7722303 | 225.6211999 | 238.1967151 | -0.153655089 |
| homeostatic | 9dpa | 60.47617882 | 88.645355 | 74.56076691 | 0.551995881 |
| homeostatic | 9dpa | 44.28679022 | 17.17167579 | 30.729233 | -1.366375206 |
| homeostatic | 9dpa | 344.5788911 | 399.7603029 | 372.169597 | 0.212749811 |
| homeostatic | 9dpa | 40.36729398 | 15.40775184 | 27.88752291 | -1.391856265 |
| homeostatic | 9dpa | 55.39144374 | 46.86830589 | 51.12987482 | -0.255347366 |
| homeostatic | 9dpa | 415.2059229 | 352.2959936 | 383.7509582 | -0.238455289 |
| homeostatic | 9dpa | 56.8596996 | 36.93720219 | 46.8984509 | -0.622876129 |
| homeostatic | 9dpa | 37.59934532 | 31.79951738 | 34.69943135 | -0.251916902 |
| homeostatic | 9dpa | 1572.32445 | 1512.832165 | 1542.578307 | -0.054485252 |

| | | | | | |
|---|---|---|---|---|---|
| homeostatic | 9dpa | 173.4626477 | 185.1276942 | 179.295171 | 0.091168083 |
| homeostatic | 9dpa | 40.66821345 | 33.6318092 | 37.15001132 | -0.269083511 |
| homeostatic | 9dpa | 299.5608922 | 281.4566668 | 290.5087795 | -0.092619162 |
| homeostatic | 9dpa | 93.0386196 | 166.4289565 | 129.733788 | 0.83904374 |
| homeostatic | 9dpa | 95.19988176 | 83.42825444 | 89.3140681 | -0.187817553 |
| homeostatic | 9dpa | 39.16129968 | 124.3784707 | 81.76988518 | 1.667157485 |
| homeostatic | 9dpa | 75.86626833 | 71.46025599 | 73.66326216 | -0.087600311 |
| homeostatic | 9dpa | 43.16943825 | 90.18761881 | 66.67852853 | 1.06268197 |
| homeostatic | 9dpa | 82.94825753 | 98.35952277 | 90.65389015 | 0.242227492 |
| homeostatic | 9dpa | 36.04476987 | 63.52534479 | 49.78505733 | 0.817509915 |
| homeostatic | 9dpa | 8981.067698 | 8496.236302 | 8738.652 | -0.079887671 |
| homeostatic | 9dpa | 73.95469207 | 34.80223715 | 54.37846461 | -1.089647431 |
| homeostatic | 9dpa | 75.27471831 | 84.56799008 | 79.9213542 | 0.163337035 |
| homeostatic | 9dpa | 26.50278711 | 84.15865004 | 55.33071857 | 1.667068999 |
| homeostatic | 9dpa | 312.9124867 | 290.7261659 | 301.8193263 | -0.100427042 |
| homeostatic | 9dpa | 40.51958694 | 33.26781938 | 36.89370316 | -0.271674181 |
| homeostatic | 9dpa | 489.1191137 | 503.4625036 | 496.2908087 | 0.045678084 |
| homeostatic | 9dpa | 9.706701443 | 30.84979855 | 20.27825 | 1.670169183 |
| homeostatic | 9dpa | 146.8185448 | 162.0792285 | 154.4488867 | 0.138622151 |
| homeostatic | 9dpa | 43.15321359 | 16.36490863 | 29.75906111 | -1.399785531 |
| homeostatic | 9dpa | 187.8580143 | 195.4477644 | 191.6528894 | 0.062655266 |
| homeostatic | 9dpa | 27.90196227 | 49.48111647 | 38.69153937 | 0.826873877 |
| homeostatic | 9dpa | 20.84167275 | 6.51169707 | 13.67668491 | -1.672131352 |
| homeostatic | 9dpa | 22.49504782 | 34.14927758 | 28.3221627 | 0.60628909 |
| homeostatic | 9dpa | 38.47214157 | 49.62701848 | 44.04958002 | 0.359919424 |
| homeostatic | 9dpa | 136.737542 | 156.5748331 | 146.6561876 | 0.199813433 |
| homeostatic | 9dpa | 80.63813024 | 91.45145954 | 86.04479489 | 0.175033176 |
| homeostatic | 9dpa | 32.56321082 | 24.16649008 | 28.36485045 | -0.435733188 |
| homeostatic | 9dpa | 77.94975497 | 24.54408896 | 51.24692196 | -1.66556262 |
| homeostatic | 9dpa | 596.4578023 | 638.3786563 | 617.4182293 | 0.099701308 |
| homeostatic | 9dpa | 69.63653424 | 63.20781854 | 66.42217639 | -0.13876387 |
| homeostatic | 9dpa | 26.30434851 | 8.268450711 | 17.28639961 | -1.669622545 |
| homeostatic | 9dpa | 48.63000702 | 54.51321681 | 51.57161192 | 0.179574821 |
| homeostatic | 9dpa | 70.42161415 | 75.59419454 | 73.00790434 | 0.091721162 |
| homeostatic | 9dpa | 2578.264783 | 2744.132393 | 2661.198588 | 0.090499237 |
| homeostatic | 9dpa | 31.44009476 | 34.80149932 | 33.12079704 | 0.15909806 |
| homeostatic | 9dpa | 31.06385991 | 17.67391771 | 24.36888881 | -0.811036138 |
| homeostatic | 9dpa | 28.20898163 | 34.00934925 | 31.10916544 | 0.266497979 |
| homeostatic | 9dpa | 26.60812822 | 55.52996853 | 41.06904838 | 1.061954064 |
| homeostatic | 9dpa | 24.06546721 | 18.60541486 | 21.33544104 | -0.375439552 |
| homeostatic | 9dpa | 522.9902617 | 505.3187766 | 514.1545192 | -0.053932224 |
| homeostatic | 9dpa | 17.69739433 | 32.51506525 | 25.10622979 | 0.875553117 |
| homeostatic | 9dpa | 15.78494224 | 50.11414213 | 32.94954218 | 1.665342236 |
| homeostatic | 9dpa | 91.70637697 | 74.49146605 | 83.09892151 | -0.298219899 |
| homeostatic | 9dpa | 46.45816722 | 14.64696983 | 30.55256853 | -1.665055704 |

| | | | | | |
|---|---|---|---|---|---|
| homeostatic | 9dpa | 115.7122207 | 130.6702468 | 123.1912337 | 0.172531873 |
| homeostatic | 9dpa | 74.46259721 | 82.76383195 | 78.61321458 | 0.146233886 |
| homeostatic | 9dpa | 267.0781775 | 257.9389559 | 262.5085667 | -0.047617278 |
| homeostatic | 9dpa | 1623.530249 | 1572.818186 | 1598.174217 | -0.044967654 |
| homeostatic | 9dpa | 120.134599 | 111.5808654 | 115.8577322 | -0.109814557 |
| homeostatic | 9dpa | 62.6311344 | 94.81943499 | 78.72528469 | 0.59905371 |
| homeostatic | 9dpa | 41.47439844 | 33.05082486 | 37.26261165 | -0.326114314 |
| homeostatic | 9dpa | 41.47439844 | 33.05082486 | 37.26261165 | -0.326114314 |
| homeostatic | 9dpa | 41.47439844 | 33.05082486 | 37.26261165 | -0.326114314 |
| homeostatic | 9dpa | 41.47439844 | 33.05082486 | 37.26261165 | -0.326114314 |
| homeostatic | 9dpa | 50.12936952 | 37.57529694 | 43.85233323 | -0.418750871 |
| homeostatic | 9dpa | 4624.587884 | 5244.71528 | 4934.651582 | 0.181772873 |
| homeostatic | 9dpa | 17.19472827 | 54.43478303 | 35.81475565 | 1.663604992 |
| homeostatic | 9dpa | 324.0647882 | 344.8331556 | 334.4489719 | 0.093587929 |
| homeostatic | 9dpa | 17.36421752 | 45.26099064 | 31.31260408 | 1.380710541 |
| homeostatic | 9dpa | 458.209375 | 279.6880123 | 368.9486937 | -0.712191073 |
| homeostatic | 9dpa | 136.5488526 | 148.8191643 | 142.6840084 | 0.123405747 |
| homeostatic | 9dpa | 75.86776116 | 80.53500734 | 78.20138425 | 0.097656341 |
| homeostatic | 9dpa | 28.81362883 | 32.99234923 | 30.90298903 | 0.211767684 |
| homeostatic | 9dpa | 58.91894775 | 48.2326852 | 53.57581648 | -0.282602934 |
| homeostatic | 9dpa | 154.7089893 | 146.3841705 | 150.5465799 | -0.090808408 |
| homeostatic | 9dpa | 72.15117973 | 64.06506376 | 68.10812174 | -0.179852609 |
| homeostatic | 9dpa | 551.6701893 | 507.8665762 | 529.7683828 | -0.117299234 |
| homeostatic | 9dpa | 16.69282231 | 52.81855572 | 34.75568902 | 1.662569911 |
| homeostatic | 9dpa | 73.19082734 | 63.8723927 | 68.53161002 | -0.189498177 |
| homeostatic | 9dpa | 8.117970295 | 25.81801087 | 16.96799058 | 1.665904385 |
| homeostatic | 9dpa | 81.82455258 | 75.81589909 | 78.82022583 | -0.112934241 |
| homeostatic | 9dpa | 81.94018588 | 101.7606758 | 91.85043084 | 0.310987997 |
| homeostatic | 9dpa | 21.35453853 | 43.83591411 | 32.59522632 | 1.036981792 |
| homeostatic | 9dpa | 12.49411959 | 22.42175927 | 17.45793943 | 0.840054503 |
| homeostatic | 9dpa | 23.51059721 | 9.016195943 | 16.26339657 | -1.376509718 |
| homeostatic | 9dpa | 856.0341928 | 797.8094557 | 826.9218242 | -0.100369821 |
| homeostatic | 9dpa | 11.97309225 | 19.68216274 | 15.8276275 | 0.723077072 |
| homeostatic | 9dpa | 77.86425118 | 44.04170061 | 60.95297589 | -0.822695132 |
| homeostatic | 9dpa | 21.69454025 | 25.43780594 | 23.56617309 | 0.232480556 |
| homeostatic | 9dpa | 820.5975874 | 841.18545 | 830.8915187 | 0.039693682 |
| homeostatic | 9dpa | 24.70937717 | 43.59465086 | 34.15201402 | 0.81930296 |
| homeostatic | 9dpa | 942.0785332 | 871.4542473 | 906.7663902 | -0.113867717 |
| homeostatic | 9dpa | 204.8562813 | 179.5102047 | 192.183243 | -0.195482021 |
| homeostatic | 9dpa | 81.15169861 | 90.07699645 | 85.61434753 | 0.138590457 |
| homeostatic | 9dpa | 27.21296588 | 47.23525664 | 37.22411126 | 0.796691228 |
| homeostatic | 9dpa | 121.8777795 | 67.64105068 | 94.75941509 | -0.849378419 |
| homeostatic | 9dpa | 59.64790111 | 50.82683383 | 55.23736747 | -0.234156118 |
| homeostatic | 9dpa | 14.18889896 | 44.83586875 | 29.51238386 | 1.660880497 |
| homeostatic | 9dpa | 275.0764458 | 309.2808049 | 292.1786253 | 0.169565107 |

| | | | | | |
|---|---|---|---|---|---|
| homeostatic | 9dpa | 167.5473786 | 181.9524225 | 174.7499006 | 0.116149952 |
| homeostatic | 9dpa | 252.485388 | 235.90496 | 244.195174 | -0.096841088 |
| homeostatic | 9dpa | 34.24472228 | 42.45914218 | 38.35193223 | 0.317732388 |
| homeostatic | 9dpa | 63.22295872 | 50.40451879 | 56.81373875 | -0.328934851 |
| homeostatic | 9dpa | 40.35653763 | 59.65457885 | 50.00555824 | 0.563986224 |
| homeostatic | 9dpa | 383.7683109 | 358.6852712 | 371.226791 | -0.097720732 |
| homeostatic | 9dpa | 158.5728042 | 179.608489 | 169.0906466 | 0.1790907 |
| homeostatic | 9dpa | 17.04450391 | 5.342930929 | 11.19371742 | -1.666051821 |
| homeostatic | 9dpa | 27.82491928 | 49.4136854 | 38.61930234 | 0.829707156 |
| homeostatic | 9dpa | 140.4785456 | 157.1799883 | 148.8292669 | 0.160162683 |
| homeostatic | 9dpa | 44.81008274 | 24.87896779 | 34.84452526 | -0.851040226 |
| homeostatic | 9dpa | 49.31740178 | 41.91980501 | 45.6186034 | -0.246874589 |
| homeostatic | 9dpa | 9.24546617 | 29.27339454 | 19.25943036 | 1.661431108 |
| homeostatic | 9dpa | 92.94717056 | 81.05231364 | 86.9997421 | -0.194960276 |
| homeostatic | 9dpa | 283.2995994 | 255.3568107 | 269.328205 | -0.148332893 |
| homeostatic | 9dpa | 611.2605385 | 587.9964913 | 599.6285149 | -0.055424023 |
| homeostatic | 9dpa | 21.57460761 | 13.81674927 | 17.69567844 | -0.629639497 |
| homeostatic | 9dpa | 32.88144497 | 27.74180535 | 30.31162516 | -0.241069136 |
| homeostatic | 9dpa | 504.6225996 | 515.2235821 | 509.9230909 | 0.032099774 |
| homeostatic | 9dpa | 58.91007585 | 22.80862331 | 40.85934958 | -1.367335426 |
| homeostatic | 9dpa | 120.9530752 | 105.6000315 | 113.2765533 | -0.197423865 |
| homeostatic | 9dpa | 32.60711884 | 49.58527682 | 41.09619783 | 0.605016503 |
| homeostatic | 9dpa | 26.76459471 | 47.25963838 | 37.01211655 | 0.820198569 |
| homeostatic | 9dpa | 222.8511658 | 258.15864 | 240.5049029 | 0.212547655 |
| homeostatic | 9dpa | 36.56421765 | 11.575831 | 24.07002432 | -1.659081134 |
| homeostatic | 9dpa | 149.7600467 | 161.0869663 | 155.4235065 | 0.107473158 |
| homeostatic | 9dpa | 13911.18638 | 15033.23278 | 14472.20958 | 0.111952695 |
| homeostatic | 9dpa | 1119.239218 | 1064.091026 | 1091.665122 | -0.07275734 |
| homeostatic | 9dpa | 40.66018243 | 12.85642755 | 26.75830499 | -1.657813398 |
| homeostatic | 9dpa | 49.85957069 | 36.45549259 | 43.15753164 | -0.447451443 |
| homeostatic | 9dpa | 411.2664515 | 379.2503719 | 395.2584117 | -0.117272403 |
| homeostatic | 9dpa | 411.2664515 | 379.2503719 | 395.2584117 | -0.117272403 |
| homeostatic | 9dpa | 90.67053345 | 163.9944957 | 127.3325146 | 0.854972079 |
| homeostatic | 9dpa | 240.1063682 | 253.5367183 | 246.8215433 | 0.07393981 |
| homeostatic | 9dpa | 50.78067686 | 37.48333882 | 44.13200784 | -0.43663193 |
| homeostatic | 9dpa | 14.69265582 | 37.94778555 | 26.32022068 | 1.370014119 |
| homeostatic | 9dpa | 762.3093539 | 794.297409 | 778.3033815 | 0.061191242 |
| homeostatic | 9dpa | 71.35438409 | 40.36558425 | 55.85998417 | -0.821301048 |
| homeostatic | 9dpa | 61.6370565 | 29.4283685 | 45.5327125 | -1.067856121 |
| homeostatic | 9dpa | 533.8814516 | 563.035495 | 548.4584733 | 0.074447891 |
| homeostatic | 9dpa | 70.92459865 | 55.92950488 | 63.42705176 | -0.349178587 |
| homeostatic | 9dpa | 18.64864475 | 8.702912487 | 13.67577862 | -1.100193569 |
| homeostatic | 9dpa | 267.616043 | 283.6756021 | 275.6458226 | 0.086364016 |
| homeostatic | 9dpa | 139.7340101 | 120.547801 | 130.1409055 | -0.213283773 |
| homeostatic | 9dpa | 36.97200477 | 30.0642649 | 33.51813484 | -0.29784754 |

| | | | | | |
|---|---|---|---|---|---|
| homeostatic | 9dpa | 27.77133962 | 22.78406973 | 25.27770467 | -0.294466113 |
| homeostatic | 9dpa | 18.15006302 | 31.36839899 | 24.759231 | 0.79174648 |
| homeostatic | 9dpa | 96.71106604 | 37.58857959 | 67.14982282 | -1.364903475 |
| homeostatic | 9dpa | 237.8665985 | 206.5704594 | 222.2185289 | -0.206621879 |
| homeostatic | 9dpa | 15.07021228 | 31.05193847 | 23.06107538 | 1.04248176 |
| homeostatic | 9dpa | 139.132096 | 116.7032189 | 127.9176574 | -0.252951709 |
| homeostatic | 9dpa | 57.38289392 | 27.91551185 | 42.64920289 | -1.038440425 |
| homeostatic | 9dpa | 17.68420213 | 37.66864804 | 27.67642509 | 1.090363915 |
| homeostatic | 9dpa | 36.90326621 | 20.6869286 | 28.79509741 | -0.836162403 |
| homeostatic | 9dpa | 68.70430557 | 80.53459642 | 74.61945099 | 0.231194545 |
| homeostatic | 9dpa | 133.7045672 | 104.3904443 | 119.0475057 | -0.36006363 |
| homeostatic | 9dpa | 65.13131953 | 85.21498096 | 75.17315025 | 0.384577196 |
| homeostatic | 9dpa | 105.8732663 | 71.78104733 | 88.8271568 | -0.561985319 |
| homeostatic | 9dpa | 272.621856 | 255.8592194 | 264.2405377 | -0.097453842 |
| homeostatic | 9dpa | 55.07365272 | 17.51282218 | 36.29323745 | -1.653222367 |
| homeostatic | 9dpa | 281.4387408 | 266.971189 | 274.2049649 | -0.079876206 |
| homeostatic | 9dpa | 256.411647 | 226.8722471 | 241.641947 | -0.180053674 |
| homeostatic | 9dpa | 53.37035974 | 47.55141374 | 50.46088674 | -0.161463793 |
| homeostatic | 9dpa | 2048.090521 | 1945.357039 | 1996.72378 | -0.074281568 |
| homeostatic | 9dpa | 237988.4742 | 248190.3455 | 243089.4098 | 0.060559292 |
| homeostatic | 9dpa | 440.8461543 | 460.2753638 | 450.560759 | 0.060242031 |
| homeostatic | 9dpa | 30.18793577 | 20.76302315 | 25.47547946 | -0.536962578 |
| homeostatic | 9dpa | 105.6820228 | 97.37914289 | 101.5305828 | -0.120416673 |
| homeostatic | 9dpa | 46.55560464 | 22.54232144 | 34.54896304 | -1.046719373 |
| homeostatic | 9dpa | 66.53957505 | 57.83806946 | 62.18882226 | -0.200679391 |
| homeostatic | 9dpa | 86.77083296 | 57.99480265 | 72.38281781 | -0.582035458 |
| homeostatic | 9dpa | 114.576947 | 167.1609135 | 140.8689302 | 0.54459248 |
| homeostatic | 9dpa | 20.42233395 | 30.44679904 | 25.4345665 | 0.574149558 |
| homeostatic | 9dpa | 292.9629102 | 323.5344848 | 308.2486975 | 0.143019402 |
| homeostatic | 9dpa | 25.40552085 | 19.86940491 | 22.63746288 | -0.359342148 |
| homeostatic | 9dpa | 31.05100305 | 64.7833484 | 47.91717572 | 1.05962427 |
| homeostatic | 9dpa | 29.78431069 | 26.89255488 | 28.33843278 | -0.154672965 |
| homeostatic | 9dpa | 59.56287478 | 40.37832892 | 49.97060185 | -0.560278759 |
| homeostatic | 9dpa | 323.2066263 | 265.600618 | 294.4036222 | -0.282167411 |
| homeostatic | 9dpa | 206.5515512 | 129.3683554 | 167.9599533 | -0.67518075 |
| homeostatic | 9dpa | 24.91358941 | 34.71167389 | 29.81263165 | 0.470427425 |
| homeostatic | 9dpa | 26.78353988 | 42.58791115 | 34.68572552 | 0.671460578 |
| homeostatic | 9dpa | 25.10929805 | 33.3097431 | 29.20952058 | 0.398158098 |
| homeostatic | 9dpa | 663.0531971 | 618.6959895 | 640.8745933 | -0.102626726 |
| homeostatic | 9dpa | 36.02771521 | 56.1204228 | 46.07406901 | 0.639543796 |
| homeostatic | 9dpa | 27.19875883 | 38.77777746 | 32.98826814 | 0.512987087 |
| homeostatic | 9dpa | 127.8867975 | 158.9318626 | 143.4093301 | 0.312293804 |
| homeostatic | 9dpa | 25.66528952 | 18.0124943 | 21.83889191 | -0.510710323 |
| homeostatic | 9dpa | 946.2917077 | 906.4988375 | 926.3952726 | -0.063821584 |
| homeostatic | 9dpa | 35.88956796 | 112.4795459 | 74.18455693 | 1.648242199 |

| | | | | | |
|---|---|---|---|---|---|
| homeostatic | 9dpa | 20.05946405 | 35.16196093 | 27.61071249 | 0.809256732 |
| homeostatic | 9dpa | 149.1626421 | 374.9358946 | 262.0492683 | 1.329848593 |
| homeostatic | 9dpa | 37.43286303 | 117.3620912 | 77.39747713 | 1.647990171 |
| homeostatic | 9dpa | 83600.74793 | 89539.27333 | 86570.01063 | 0.099013836 |
| homeostatic | 9dpa | 38.96779539 | 26.10889237 | 32.53834388 | -0.571421134 |
| homeostatic | 9dpa | 58.79552785 | 32.33712314 | 45.56632549 | -0.863866809 |
| homeostatic | 9dpa | 338.0892295 | 362.9691743 | 350.5292019 | 0.100038835 |
| homeostatic | 9dpa | 230.7579376 | 207.3958159 | 219.0768767 | -0.151654575 |
| homeostatic | 9dpa | 101.8309675 | 77.84147052 | 89.83621899 | -0.385368054 |
| homeostatic | 9dpa | 273.4386462 | 299.6950079 | 286.566827 | 0.131073146 |
| homeostatic | 9dpa | 656.4802578 | 607.0019732 | 631.7411155 | -0.111936612 |
| homeostatic | 9dpa | 159.9183414 | 140.6389868 | 150.2786641 | -0.189419496 |
| homeostatic | 9dpa | 449.9286845 | 467.7017813 | 458.8152329 | 0.058823912 |
| homeostatic | 9dpa | 60.87025951 | 72.75751697 | 66.81388824 | 0.262485181 |
| homeostatic | 9dpa | 14.71612939 | 25.59673055 | 20.15642997 | 0.79487771 |
| homeostatic | 9dpa | 35.52674791 | 32.49456162 | 34.01065476 | -0.136360191 |
| homeostatic | 9dpa | 855.0722448 | 811.23294 | 833.1525924 | -0.076471144 |
| homeostatic | 9dpa | 39.43959762 | 19.39484392 | 29.41722077 | -1.021777841 |
| homeostatic | 9dpa | 27.12210193 | 20.92114174 | 24.02162183 | -0.370200637 |
| homeostatic | 9dpa | 27.75939975 | 13.42843928 | 20.59391951 | -1.045718102 |
| homeostatic | 9dpa | 49.44245856 | 37.08187773 | 43.26216814 | -0.417338768 |
| homeostatic | 9dpa | 32.65373925 | 29.7942467 | 31.22399298 | -0.150261913 |
| homeostatic | 9dpa | 271.8255224 | 297.2338448 | 284.5296836 | 0.129972755 |
| homeostatic | 9dpa | 45.1175404 | 30.05692168 | 37.58723104 | -0.589408395 |
| homeostatic | 9dpa | 65.42842606 | 77.82101603 | 71.62472104 | 0.244638006 |
| homeostatic | 9dpa | 210.2689907 | 192.6331409 | 201.4510658 | -0.126741223 |
| homeostatic | 9dpa | 3583.677848 | 3385.897215 | 3484.787531 | -0.081517789 |
| homeostatic | 9dpa | 192.3048915 | 208.9744118 | 200.6396517 | 0.114237989 |
| homeostatic | 9dpa | 24.52252053 | 18.96177148 | 21.74214601 | -0.367336321 |
| homeostatic | 9dpa | 208.5165107 | 198.6673671 | 203.5919389 | -0.069010293 |
| homeostatic | 9dpa | 881.6413899 | 924.5187452 | 903.0800675 | 0.070622742 |
| homeostatic | 9dpa | 30.49644602 | 14.84708508 | 22.67176555 | -1.034802186 |
| homeostatic | 9dpa | 39.5784321 | 43.27382178 | 41.42612694 | 0.125231987 |
| homeostatic | 9dpa | 76.93204578 | 85.62388679 | 81.27796628 | 0.154994554 |
| homeostatic | 9dpa | 125.4039589 | 114.1029074 | 119.7534331 | -0.138016455 |
| homeostatic | 9dpa | 28.69582831 | 23.43085039 | 26.06333935 | -0.305257854 |
| homeostatic | 9dpa | 88.04586432 | 101.4882673 | 94.76706579 | 0.198331295 |
| homeostatic | 9dpa | 57.56705337 | 18.36632507 | 37.96668922 | -1.646222997 |
| homeostatic | 9dpa | 76.32545508 | 30.22095307 | 53.27320407 | -1.334473747 |
| homeostatic | 9dpa | 114.7807777 | 92.72864105 | 103.7547094 | -0.305893302 |
| homeostatic | 9dpa | 345.5131616 | 364.0364535 | 354.7748076 | 0.074974322 |
| homeostatic | 9dpa | 59.22170197 | 70.18443604 | 64.70306901 | 0.245337879 |
| homeostatic | 9dpa | 94.29203515 | 45.23367566 | 69.76285541 | -1.059672392 |
| homeostatic | 9dpa | 1205.462971 | 1236.652811 | 1221.057891 | 0.037425134 |
| homeostatic | 9dpa | 18.442556 | 5.843830704 | 12.14319335 | -1.651430942 |

| | | | | | |
|---|---|---|---|---|---|
| homeostatic | 9dpa | 49.22687546 | 15.73615906 | 32.48151726 | -1.645776111 |
| homeostatic | 9dpa | 58.58859245 | 48.80928515 | 53.6989388 | -0.269398182 |
| homeostatic | 9dpa | 34.86536024 | 38.38742145 | 36.62639084 | 0.125986678 |
| homeostatic | 9dpa | 137.0774879 | 148.3755431 | 142.7265155 | 0.116390933 |
| homeostatic | 9dpa | 9.470965344 | 29.71481988 | 19.59289261 | 1.647844552 |
| homeostatic | 9dpa | 218.1911774 | 264.5668276 | 241.3790025 | 0.276682258 |
| homeostatic | 9dpa | 12.20974541 | 26.09500886 | 19.15237713 | 1.100163962 |
| homeostatic | 9dpa | 29.97392191 | 33.8827853 | 31.9283536 | 0.19625561 |
| homeostatic | 9dpa | 174.2078443 | 129.3423358 | 151.7750901 | -0.428378156 |
| homeostatic | 9dpa | 49.42861836 | 38.01440581 | 43.72151209 | -0.371321476 |
| homeostatic | 9dpa | 704.789234 | 535.7114913 | 620.2503626 | -0.395899491 |
| homeostatic | 9dpa | 57.14014223 | 39.16981551 | 48.15497887 | -0.540458871 |
| homeostatic | 9dpa | 53.58262668 | 60.11243789 | 56.84753229 | 0.152243084 |
| homeostatic | 9dpa | 39.42568994 | 23.11498736 | 31.27033865 | -0.768183417 |
| homeostatic | 9dpa | 30.55074487 | 9.779142658 | 20.16494377 | -1.646903626 |
| homeostatic | 9dpa | 23.84517335 | 7.614270513 | 15.72972193 | -1.648171692 |
| homeostatic | 9dpa | 209.7365677 | 196.052561 | 202.8945644 | -0.098052294 |
| homeostatic | 9dpa | 23.08662756 | 13.40285926 | 18.24474341 | -0.782488462 |
| homeostatic | 9dpa | 63.01132972 | 155.1497148 | 109.0805223 | 1.300035312 |
| homeostatic | 9dpa | 26.51970766 | 31.56483448 | 29.04227107 | 0.247153863 |
| homeostatic | 9dpa | 71.56235409 | 66.14942994 | 68.85589202 | -0.107341807 |
| homeostatic | 9dpa | 2144.7216 | 2261.943372 | 2203.332486 | 0.076481615 |
| homeostatic | 9dpa | 359.4992272 | 378.834763 | 369.1669951 | 0.081674577 |
| homeostatic | 9dpa | 207.7956216 | 105.4226106 | 156.6091161 | -0.979499046 |
| homeostatic | 9dpa | 12.85345297 | 32.76589985 | 22.80967641 | 1.347771692 |
| homeostatic | 9dpa | 311.4677008 | 326.2249798 | 318.8463403 | 0.067583718 |
| homeostatic | 9dpa | 33.67532809 | 21.91064675 | 27.79298742 | -0.626034171 |
| homeostatic | 9dpa | 51.70775359 | 25.39320011 | 38.55047685 | -1.023571239 |
| homeostatic | 9dpa | 445.0120983 | 418.9700221 | 431.9910602 | -0.088377789 |
| homeostatic | 9dpa | 22.55069854 | 7.179563436 | 14.86513099 | -1.645800296 |
| homeostatic | 9dpa | 81.57980953 | 67.15202968 | 74.36591961 | -0.277213818 |
| homeostatic | 9dpa | 46.11045781 | 22.01910006 | 34.06477893 | -1.065575656 |
| homeostatic | 9dpa | 80.71512732 | 67.5547712 | 74.13494926 | -0.255128972 |
| homeostatic | 9dpa | 121.5145464 | 81.48248139 | 101.4985139 | -0.577180126 |
| homeostatic | 9dpa | 141.3978821 | 115.7825969 | 128.5902395 | -0.287133787 |
| homeostatic | 9dpa | 153.5282061 | 103.4644501 | 128.4963281 | -0.568655392 |
| homeostatic | 9dpa | 38.17022951 | 57.18741083 | 47.67882017 | 0.581613033 |
| homeostatic | 9dpa | 47.17068421 | 15.11945273 | 31.14506847 | -1.641456022 |
| homeostatic | 9dpa | 57.35976857 | 32.18443444 | 44.7721015 | -0.831736445 |
| homeostatic | 9dpa | 37.11366785 | 11.91833011 | 24.51599898 | -1.642183657 |
| homeostatic | 9dpa | 66.97872672 | 77.7411808 | 72.35995376 | 0.223444036 |
| homeostatic | 9dpa | 221.7388528 | 243.4610644 | 232.5999586 | 0.136809183 |
| homeostatic | 9dpa | 26.91044561 | 31.90493396 | 29.40768979 | 0.255262639 |
| homeostatic | 9dpa | 44.71773402 | 30.30519842 | 37.51146622 | -0.557996735 |
| homeostatic | 9dpa | 102.1817418 | 48.01524116 | 75.09849147 | -1.089532465 |

| | | | | | |
|---|---|---|---|---|---|
| homeostatic | 9dpa | 1769.869036 | 1837.403115 | 1803.636075 | 0.054245801 |
| homeostatic | 9dpa | 9.459265974 | 24.27718463 | 16.8682253 | 1.362333617 |
| homeostatic | 9dpa | 114.5000068 | 91.76089149 | 103.1304492 | -0.318183356 |
| homeostatic | 9dpa | 84.8700189 | 58.27579733 | 71.57290811 | -0.541967475 |
| homeostatic | 9dpa | 219.6420423 | 209.7407476 | 214.6913949 | -0.071154105 |
| homeostatic | 9dpa | 105.2559311 | 99.62268757 | 102.4393093 | -0.07762265 |
| homeostatic | 9dpa | 40.91946579 | 60.58427904 | 50.75187241 | 0.566363419 |
| homeostatic | 9dpa | 56.73756943 | 61.37594346 | 59.05675645 | 0.11351519 |
| homeostatic | 9dpa | 114.2058022 | 109.0924181 | 111.6491101 | -0.079839874 |
| homeostatic | 9dpa | 107.0394624 | 93.4006394 | 100.2200509 | -0.195224979 |
| homeostatic | 9dpa | 1044.538775 | 720.2186656 | 882.3787205 | -0.536638885 |
| homeostatic | 9dpa | 105.4594921 | 33.92140109 | 69.69044661 | -1.637598758 |
| homeostatic | 9dpa | 65.03381971 | 69.44211999 | 67.23796985 | 0.099210562 |
| homeostatic | 9dpa | 25.07566544 | 8.032209262 | 16.55393735 | -1.642362587 |
| homeostatic | 9dpa | 112.5544194 | 143.2121679 | 127.8832936 | 0.347948724 |
| homeostatic | 9dpa | 821.348974 | 765.0837815 | 793.2163777 | -0.101056737 |
| homeostatic | 9dpa | 112.2728637 | 105.3002314 | 108.7865475 | -0.100115114 |
| homeostatic | 9dpa | 28.48999342 | 9.137124615 | 18.81355902 | -1.641242262 |
| homeostatic | 9dpa | 4421.561844 | 4844.707276 | 4633.13456 | 0.13189253 |
| homeostatic | 9dpa | 51.01030836 | 29.29917191 | 40.15474013 | -0.796314075 |
| homeostatic | 9dpa | 4984.968011 | 4856.905023 | 4920.936517 | -0.037301414 |
| homeostatic | 9dpa | 78.18443565 | 53.33417696 | 65.75930631 | -0.552547874 |
| homeostatic | 9dpa | 29.63012491 | 63.1922903 | 46.41120761 | 1.091923816 |
| homeostatic | 9dpa | 481.1394562 | 534.3040258 | 507.721741 | 0.15018667 |
| homeostatic | 9dpa | 28.76030803 | 58.75246909 | 43.75638856 | 1.031643211 |
| homeostatic | 9dpa | 2201.39887 | 2143.792038 | 2172.595454 | -0.039587376 |
| homeostatic | 9dpa | 23.71131425 | 13.79123633 | 18.75127529 | -0.780906024 |
| homeostatic | 9dpa | 450.3601748 | 465.7373321 | 458.0487534 | 0.04972055 |
| homeostatic | 9dpa | 37.94808412 | 48.74806392 | 43.34807402 | 0.364418206 |
| homeostatic | 9dpa | 53.95799463 | 83.54834278 | 68.75316871 | 0.627974937 |
| homeostatic | 9dpa | 12.24140303 | 38.11078218 | 25.1760926 | 1.63898103 |
| homeostatic | 9dpa | 1024.450831 | 979.6667379 | 1002.058784 | -0.063873302 |
| homeostatic | 9dpa | 45.47119289 | 79.55477485 | 62.51298387 | 0.806458471 |
| homeostatic | 9dpa | 86.78352352 | 79.78171537 | 83.28261944 | -0.128354079 |
| homeostatic | 9dpa | 65.15491149 | 55.28676713 | 60.22083931 | -0.243005861 |
| homeostatic | 9dpa | 105.3429996 | 113.4967469 | 109.4198732 | 0.10755657 |
| homeostatic | 9dpa | 49.74262217 | 33.16735134 | 41.45498676 | -0.582276696 |
| homeostatic | 9dpa | 26.63933434 | 45.77666491 | 36.20799962 | 0.779205132 |
| homeostatic | 9dpa | 24.51793784 | 7.86807953 | 16.19300869 | -1.640644267 |
| homeostatic | 9dpa | 1757.283015 | 2204.692916 | 1980.987966 | 0.327240005 |
| homeostatic | 9dpa | 30.43302576 | 63.31021257 | 46.87161917 | 1.055116943 |
| homeostatic | 9dpa | 31.08698202 | 37.13955908 | 34.11327055 | 0.27277697 |
| homeostatic | 9dpa | 20.97142326 | 65.26358768 | 43.11750547 | 1.63638327 |
| homeostatic | 9dpa | 92.53763008 | 73.85273964 | 83.19518486 | -0.323491023 |
| homeostatic | 9dpa | 146.3375621 | 153.8371356 | 150.0873489 | 0.076261126 |

| | | | | | |
| --- | --- | --- | --- | --- | --- |
| homeostatic | 9dpa | 40.85897014 | 52.90182847 | 46.88039931 | 0.369713314 |
| homeostatic | 9dpa | 59.58930823 | 65.9945729 | 62.79194056 | 0.145835579 |
| homeostatic | 9dpa | 202.6498321 | 181.284949 | 191.9673906 | -0.162782184 |
| homeostatic | 9dpa | 25.99186483 | 38.01293953 | 32.00240218 | 0.548117139 |
| homeostatic | 9dpa | 31.97250649 | 54.89708586 | 43.43479618 | 0.777214075 |
| homeostatic | 9dpa | 233.3664714 | 281.0468751 | 257.2066733 | 0.268640936 |
| homeostatic | 9dpa | 84.68157423 | 33.31517394 | 58.99837408 | -1.345943445 |
| homeostatic | 9dpa | 25.5406612 | 38.10656993 | 31.82361556 | 0.578189603 |
| homeostatic | 9dpa | 38.74245706 | 33.61875036 | 36.18060371 | -0.196014673 |
| homeostatic | 9dpa | 121.8198836 | 101.747276 | 111.7835798 | -0.255552263 |
| homeostatic | 9dpa | 21.0397722 | 36.60741629 | 28.82359425 | 0.799534528 |
| homeostatic | 9dpa | 105.7907345 | 95.2809072 | 100.5358209 | -0.158967652 |
| homeostatic | 9dpa | 20.25979395 | 35.00087351 | 27.63033373 | 0.788337921 |
| homeostatic | 9dpa | 74.18201607 | 58.85649677 | 66.51925642 | -0.340145958 |
| homeostatic | 9dpa | 43.21313316 | 16.98399781 | 30.09856549 | -1.348749948 |
| homeostatic | 9dpa | 554.6846436 | 579.9335405 | 567.3090921 | 0.066420079 |
| homeostatic | 9dpa | 16.56727652 | 28.26989742 | 22.41858697 | 0.771908658 |
| homeostatic | 9dpa | 83.07914764 | 54.39891109 | 68.73902936 | -0.610798104 |
| homeostatic | 9dpa | 27.75629653 | 58.19229106 | 42.97429379 | 1.0689583 |
| homeostatic | 9dpa | 99.73285844 | 109.0553238 | 104.3940911 | 0.132013929 |
| homeostatic | 9dpa | 52.47292125 | 46.3124697 | 49.39269547 | -0.17914946 |
| homeostatic | 9dpa | 192.3081124 | 215.5366879 | 203.9224002 | 0.163316063 |
| homeostatic | 9dpa | 385.5688337 | 362.0767203 | 373.822777 | -0.089512763 |
| homeostatic | 9dpa | 32.66977094 | 44.36779521 | 38.51878307 | 0.436082826 |
| homeostatic | 9dpa | 592.2611479 | 684.1779579 | 638.2195529 | 0.208410274 |
| homeostatic | 9dpa | 197.8099425 | 173.4770851 | 185.6435138 | -0.187177122 |
| homeostatic | 9dpa | 45.87967754 | 22.13186594 | 34.00577174 | -1.052915012 |
| homeostatic | 9dpa | 68.49648457 | 74.63251768 | 71.56450113 | 0.115282128 |
| homeostatic | 9dpa | 44.10403671 | 47.65740293 | 45.88071982 | 0.118240596 |
| homeostatic | 9dpa | 95.83555984 | 132.7920771 | 114.3138185 | 0.470371448 |
| homeostatic | 9dpa | 128.1199703 | 139.0365769 | 133.5782736 | 0.115632991 |
| homeostatic | 9dpa | 35.22485776 | 13.93824548 | 24.58155162 | -1.337269403 |
| homeostatic | 9dpa | 35.11325444 | 60.14350198 | 47.62837821 | 0.776331254 |
| homeostatic | 9dpa | 130.0654642 | 96.8718053 | 113.4686348 | -0.420988055 |
| homeostatic | 9dpa | 57.01397009 | 22.87442304 | 39.94419657 | -1.314911785 |
| homeostatic | 9dpa | 296.1412249 | 277.6914894 | 286.9163572 | -0.08730357 |
| homeostatic | 9dpa | 22.98216478 | 28.22028169 | 25.60122323 | 0.282218202 |
| homeostatic | 9dpa | 47.6915715 | 55.70522258 | 51.69839704 | 0.224259081 |
| homeostatic | 9dpa | 36.10564629 | 46.85110325 | 41.47837477 | 0.372936318 |
| homeostatic | 9dpa | 70.82322879 | 75.58067612 | 73.20195246 | 0.08802675 |
| homeostatic | 9dpa | 35.66226911 | 24.61160017 | 30.13693464 | -0.534239856 |
| homeostatic | 9dpa | 34.3593143 | 42.50769872 | 38.43350651 | 0.303202078 |
| homeostatic | 9dpa | 484.0153229 | 463.8668428 | 473.9410828 | -0.060694691 |
| homeostatic | 9dpa | 24.24631091 | 42.08822306 | 33.16726699 | 0.796200158 |
| homeostatic | 9dpa | 49.04466706 | 15.82817708 | 32.43642207 | -1.631366952 |

| | | | | | |
|---|---|---|---|---|---|
| homeostatic | 9dpa | 28.01667163 | 31.12433849 | 29.57050506 | 0.150139371 |
| homeostatic | 9dpa | 35.07226459 | 73.58419457 | 54.32822958 | 1.068832743 |
| homeostatic | 9dpa | 26.8637176 | 56.35570651 | 41.60971205 | 1.068966844 |
| homeostatic | 9dpa | 18.58139991 | 57.50616483 | 38.04378237 | 1.630520269 |
| homeostatic | 9dpa | 9.613756109 | 29.83519195 | 19.72447403 | 1.63314523 |
| homeostatic | 9dpa | 11.27495874 | 34.97713169 | 23.12604522 | 1.632191581 |
| homeostatic | 9dpa | 262.5058411 | 278.9201458 | 270.7129934 | 0.085807135 |
| homeostatic | 9dpa | 166.21851 | 94.01124263 | 130.1148763 | -0.822583082 |
| homeostatic | 9dpa | 104.1089142 | 115.4891589 | 109.7990366 | 0.153393157 |
| homeostatic | 9dpa | 23.72105942 | 34.49826569 | 29.10966255 | 0.542826412 |
| homeostatic | 9dpa | 87.02812701 | 33.76645334 | 60.39729017 | -1.366720266 |
| homeostatic | 9dpa | 110.2188552 | 74.4000306 | 92.30944288 | -0.56636211 |
| homeostatic | 9dpa | 28.4750125 | 25.10197824 | 26.78849537 | -0.184649135 |
| homeostatic | 9dpa | 186.1836864 | 175.5355409 | 180.8596136 | -0.088531674 |
| homeostatic | 9dpa | 56.66555344 | 52.25859507 | 54.46207425 | -0.112922942 |
| homeostatic | 9dpa | 69.60572644 | 80.09267669 | 74.84920157 | 0.193434842 |
| homeostatic | 9dpa | 42.24250953 | 23.76931578 | 33.00591266 | -0.830290013 |
| homeostatic | 9dpa | 22.6887734 | 32.33725741 | 27.5130154 | 0.50237396 |
| homeostatic | 9dpa | 17.32740863 | 26.00291648 | 21.66516256 | 0.581337493 |
| homeostatic | 9dpa | 44.21999881 | 38.44879788 | 41.33439835 | -0.19734102 |
| homeostatic | 9dpa | 13.52995049 | 41.89094113 | 27.71044581 | 1.629658598 |
| homeostatic | 9dpa | 139.8667803 | 151.877915 | 145.8723477 | 0.112925112 |
| homeostatic | 9dpa | 67.27611584 | 78.66136567 | 72.96874075 | 0.226500658 |
| homeostatic | 9dpa | 44.13828083 | 29.32882833 | 36.73355458 | -0.588642784 |
| homeostatic | 9dpa | 36.35915994 | 23.91249701 | 30.13582847 | -0.598002515 |
| homeostatic | 9dpa | 31.22885579 | 15.24909601 | 23.2389759 | -1.03242858 |
| homeostatic | 9dpa | 42.99001362 | 48.37029369 | 45.68015366 | 0.168405345 |
| homeostatic | 9dpa | 85.47046138 | 74.40666949 | 79.93856544 | -0.201898159 |
| homeostatic | 9dpa | 23.7239932 | 28.01766548 | 25.87082934 | 0.229139635 |
| homeostatic | 9dpa | 94.1990563 | 114.5035862 | 104.3513212 | 0.28063645 |
| homeostatic | 9dpa | 104.0695477 | 70.18529173 | 87.12741973 | -0.569703342 |
| homeostatic | 9dpa | 81.04967292 | 39.1240625 | 60.08686771 | -1.051017246 |
| homeostatic | 9dpa | 99.14240492 | 92.7764318 | 95.95941836 | -0.103211183 |
| homeostatic | 9dpa | 8.597364135 | 26.60242403 | 17.59989408 | 1.631096894 |
| homeostatic | 9dpa | 308.9056682 | 151.898899 | 230.4022836 | -1.023822442 |
| homeostatic | 9dpa | 11239.40858 | 10559.27505 | 10899.34182 | -0.089913306 |
| homeostatic | 9dpa | 209.3484675 | 226.2320124 | 217.79024 | 0.111836948 |
| homeostatic | 9dpa | 60.72036454 | 74.07579586 | 67.3980802 | 0.289062068 |
| homeostatic | 9dpa | 609.7807975 | 549.0875576 | 579.4341775 | -0.15304188 |
| homeostatic | 9dpa | 609.7807975 | 549.0875576 | 579.4341775 | -0.15304188 |
| homeostatic | 9dpa | 60.25711265 | 54.44512141 | 57.35111703 | -0.153013659 |
| homeostatic | 9dpa | 78.71268117 | 52.30201497 | 65.50734807 | -0.590149539 |
| homeostatic | 9dpa | 67.11269881 | 43.05598699 | 55.0843429 | -0.641018966 |
| homeostatic | 9dpa | 1595.66554 | 1540.376612 | 1568.021076 | -0.04890755 |
| homeostatic | 9dpa | 341.1543948 | 394.972207 | 368.0633009 | 0.209359397 |

| | | | | | |
|---|---|---|---|---|---|
| homeostatic | 9dpa | 76.79645041 | 50.41542682 | 63.60593862 | -0.607615679 |
| homeostatic | 9dpa | 24.20459235 | 49.73761035 | 36.97110135 | 1.039792445 |
| homeostatic | 9dpa | 38.88265655 | 45.297339 | 42.08999778 | 0.224463548 |
| homeostatic | 9dpa | 80.36782925 | 31.22275262 | 55.79529093 | -1.361984839 |
| homeostatic | 9dpa | 28.27671058 | 22.47775094 | 25.37723076 | -0.336279468 |
| homeostatic | 9dpa | 8.682108761 | 22.51504936 | 15.59857906 | 1.373660795 |
| homeostatic | 9dpa | 13.03471337 | 40.23270579 | 26.63370958 | 1.626079229 |
| homeostatic | 9dpa | 227.6175946 | 149.1194378 | 188.3685162 | -0.609886129 |
| homeostatic | 9dpa | 64.08905804 | 94.32183551 | 79.20544677 | 0.556592285 |
| homeostatic | 9dpa | 39.37061457 | 12.75703824 | 26.0638264 | -1.625491239 |
| homeostatic | 9dpa | 113.0816702 | 96.40644116 | 104.7440557 | -0.233025424 |
| homeostatic | 9dpa | 243.9949261 | 261.0234541 | 252.5091901 | 0.099593528 |
| homeostatic | 9dpa | 64.10860876 | 91.8901675 | 77.99938813 | 0.520109846 |
| homeostatic | 9dpa | 144.4527613 | 153.3697157 | 148.9112385 | 0.088664784 |
| homeostatic | 9dpa | 50.93438907 | 20.30472137 | 35.61955522 | -1.327375972 |
| homeostatic | 9dpa | 21.80001176 | 44.03731139 | 32.91866157 | 1.015427459 |
| homeostatic | 9dpa | 48.30098419 | 60.18976632 | 54.24537526 | 0.310394026 |
| homeostatic | 9dpa | 176.5970703 | 209.9230267 | 193.2600485 | 0.251044892 |
| homeostatic | 9dpa | 251.8076095 | 162.6221971 | 207.2149033 | -0.629677787 |
| homeostatic | 9dpa | 460.6757843 | 369.9666421 | 415.3212132 | -0.315020826 |
| homeostatic | 9dpa | 62.08787606 | 56.43484306 | 59.26135956 | -0.125701883 |
| homeostatic | 9dpa | 27.71005808 | 8.977175058 | 18.34361657 | -1.626105325 |
| homeostatic | 9dpa | 35.39209255 | 30.64631962 | 33.01920609 | -0.204224657 |
| homeostatic | 9dpa | 1000.073877 | 1025.924256 | 1012.999067 | 0.035673141 |
| homeostatic | 9dpa | 183.0943079 | 120.7642933 | 151.9293006 | -0.601096759 |
| homeostatic | 9dpa | 39.63664485 | 27.81954006 | 33.72809246 | -0.507104716 |
| homeostatic | 9dpa | 39.63664485 | 27.81954006 | 33.72809246 | -0.507104716 |
| homeostatic | 9dpa | 39.63664485 | 27.81954006 | 33.72809246 | -0.507104716 |
| homeostatic | 9dpa | 39.63664485 | 27.81954006 | 33.72809246 | -0.507104716 |
| homeostatic | 9dpa | 34.42988232 | 38.31218851 | 36.37103542 | 0.135565864 |
| homeostatic | 9dpa | 76.72544231 | 87.42320164 | 82.07432198 | 0.186434499 |
| homeostatic | 9dpa | 46.03537067 | 97.08424199 | 71.55980633 | 1.076613748 |
| homeostatic | 9dpa | 84.85776101 | 104.8927358 | 94.87524842 | 0.305790739 |
| homeostatic | 9dpa | 184.6820715 | 196.1547889 | 190.4184302 | 0.088443262 |
| homeostatic | 9dpa | 29.20820845 | 34.21829768 | 31.71325307 | 0.236898017 |
| homeostatic | 9dpa | 26.96572145 | 40.6107548 | 33.78823812 | 0.588711961 |
| homeostatic | 9dpa | 85.2804258 | 79.19270898 | 82.23656739 | -0.117396858 |
| homeostatic | 9dpa | 22.34614732 | 31.49729216 | 26.92171974 | 0.494473387 |
| homeostatic | 9dpa | 176.2441156 | 118.5118542 | 147.3779849 | -0.573522641 |
| homeostatic | 9dpa | 55.22131625 | 66.55028458 | 60.88580042 | 0.277083815 |
| homeostatic | 9dpa | 12.62327237 | 32.56974519 | 22.59650878 | 1.364479715 |
| homeostatic | 9dpa | 672.7744059 | 642.4491253 | 657.6117656 | -0.065121051 |
| homeostatic | 9dpa | 71.00887503 | 23.09662056 | 47.05274779 | -1.620696492 |
| homeostatic | 9dpa | 33.38980642 | 23.35381602 | 28.37181122 | -0.513329387 |
| homeostatic | 9dpa | 34.71698283 | 27.78391675 | 31.25044979 | -0.326097007 |

| | | | | | |
|---|---|---|---|---|---|
| homeostatic | 9dpa | 33.86166646 | 22.45156454 | 28.1566155 | -0.598271611 |
| homeostatic | 9dpa | 33.86166646 | 22.45156454 | 28.1566155 | -0.598271611 |
| homeostatic | 9dpa | 33.86166646 | 22.45156454 | 28.1566155 | -0.598271611 |
| homeostatic | 9dpa | 45.45144076 | 78.82522393 | 62.13833234 | 0.795296533 |
| homeostatic | 9dpa | 95.31620742 | 74.64615312 | 84.98118027 | -0.35110904 |
| homeostatic | 9dpa | 30.142926 | 37.54016903 | 33.84154752 | 0.319013127 |
| homeostatic | 9dpa | 43.3829238 | 33.61778677 | 38.50035528 | -0.366248951 |
| homeostatic | 9dpa | 458.4598005 | 476.1029171 | 467.2813588 | 0.056941459 |
| homeostatic | 9dpa | 196.1679741 | 183.9286719 | 190.048323 | -0.093762178 |
| homeostatic | 9dpa | 196.1679741 | 183.9286719 | 190.048323 | -0.093762178 |
| homeostatic | 9dpa | 103.5379731 | 59.03892747 | 81.28845029 | -0.808606806 |
| homeostatic | 9dpa | 117.924465 | 141.0766567 | 129.5005609 | 0.260230316 |
| homeostatic | 9dpa | 18.44801848 | 56.70541812 | 37.5767183 | 1.619999382 |
| homeostatic | 9dpa | 259.3555015 | 214.1999902 | 236.7777458 | -0.274671719 |
| homeostatic | 9dpa | 94.57400385 | 100.1981878 | 97.38609584 | 0.075966036 |
| homeostatic | 9dpa | 47.83491014 | 31.64929351 | 39.74210183 | -0.59162651 |
| homeostatic | 9dpa | 37.06825091 | 33.58189499 | 35.32507295 | -0.147033752 |
| homeostatic | 9dpa | 31.93694069 | 28.44863519 | 30.19278794 | -0.175315673 |
| homeostatic | 9dpa | 142.9101288 | 220.364571 | 181.6373499 | 0.624857721 |
| homeostatic | 9dpa | 102.00008 | 68.20106164 | 85.10057081 | -0.582542019 |
| homeostatic | 9dpa | 41.31904423 | 19.80182046 | 30.56043234 | -1.064895172 |
| homeostatic | 9dpa | 57.42065178 | 62.07905175 | 59.74985177 | 0.105723459 |
| homeostatic | 9dpa | 50.28387826 | 59.27554661 | 54.77971244 | 0.226834828 |
| homeostatic | 9dpa | 1906.884542 | 1867.664947 | 1887.274744 | -0.02774786 |
| homeostatic | 9dpa | 59.63405013 | 64.35637942 | 61.99521477 | 0.09940386 |
| homeostatic | 9dpa | 21.44644647 | 27.88256854 | 24.6645075 | 0.372237002 |
| homeostatic | 9dpa | 140.0795949 | 152.307187 | 146.1933909 | 0.119002544 |
| homeostatic | 9dpa | 13.89837396 | 24.77168864 | 19.3350313 | 0.837054825 |
| homeostatic | 9dpa | 13793.20734 | 14221.80872 | 14007.50803 | 0.044195111 |
| homeostatic | 9dpa | 456.9531712 | 479.7973938 | 468.3752825 | 0.065778902 |
| homeostatic | 9dpa | 810.0876393 | 746.4671392 | 778.2773893 | -0.118430145 |
| homeostatic | 9dpa | 309.4662963 | 294.8747365 | 302.1705164 | -0.075573141 |
| homeostatic | 9dpa | 25.02260799 | 30.78162479 | 27.90211639 | 0.300425932 |
| homeostatic | 9dpa | 53.36274853 | 17.36452552 | 35.36363703 | -1.617537195 |
| homeostatic | 9dpa | 45.5948724 | 77.90036613 | 61.74761927 | 0.772681532 |
| homeostatic | 9dpa | 66266.2127 | 70950.45447 | 68608.33359 | 0.09854353 |
| homeostatic | 9dpa | 322.7131831 | 337.1536884 | 329.9334357 | 0.062843685 |
| homeostatic | 9dpa | 1393.858032 | 1443.861585 | 1418.859808 | 0.049828339 |
| homeostatic | 9dpa | 102.1033442 | 136.3334774 | 119.2184108 | 0.414825259 |
| homeostatic | 9dpa | 591.1974846 | 569.7464746 | 580.4719796 | -0.050186593 |
| homeostatic | 9dpa | 233.9128037 | 284.5677981 | 259.2403009 | 0.283153926 |
| homeostatic | 9dpa | 17.38535739 | 43.54176129 | 30.46355934 | 1.32494226 |
| homeostatic | 9dpa | 19.69639256 | 29.77306651 | 24.73472953 | 0.593964613 |
| homeostatic | 9dpa | 20.97142326 | 64.33377864 | 42.65260095 | 1.615696954 |
| homeostatic | 9dpa | 157.507785 | 103.8326802 | 130.6702326 | -0.602513171 |

| | | | | | |
|---|---|---|---|---|---|
| homeostatic | 9dpa | 1463.696697 | 1519.568142 | 1491.632419 | 0.052593921 |
| homeostatic | 9dpa | 60.63529052 | 40.16717689 | 50.4012337 | -0.590404068 |
| homeostatic | 9dpa | 24.58723316 | 30.9928833 | 27.79005823 | 0.345654696 |
| homeostatic | 9dpa | 85.25711089 | 49.49684259 | 67.37697674 | -0.784296796 |
| homeostatic | 9dpa | 143.7442475 | 99.44297911 | 121.5936133 | -0.530760859 |
| homeostatic | 9dpa | 26.60368453 | 23.78023045 | 25.19195749 | -0.163895062 |
| homeostatic | 9dpa | 30.89338696 | 94.57555976 | 62.73447336 | 1.613424367 |
| homeostatic | 9dpa | 28.95408266 | 34.84273075 | 31.8984067 | 0.262717758 |
| homeostatic | 9dpa | 79.43924414 | 71.48834244 | 75.46379329 | -0.163479057 |
| homeostatic | 9dpa | 51.15057944 | 56.4636355 | 53.80710747 | 0.13888685 |
| homeostatic | 9dpa | 119.5686028 | 104.7380126 | 112.1533077 | -0.192290979 |
| homeostatic | 9dpa | 27.65149387 | 55.96130931 | 41.80640159 | 1.01723122 |
| homeostatic | 9dpa | 1644.628283 | 1591.788744 | 1618.208514 | -0.045132112 |
| homeostatic | 9dpa | 155.9666968 | 139.0484644 | 147.5075806 | -0.159348399 |
| homeostatic | 9dpa | 29.8215473 | 60.85883409 | 45.34019069 | 1.028882349 |
| homeostatic | 9dpa | 26.43334191 | 65.45825226 | 45.94579709 | 1.308079201 |
| homeostatic | 9dpa | 2452.910941 | 2652.709116 | 2552.810028 | 0.113215998 |
| homeostatic | 9dpa | 33.94347883 | 58.40894497 | 46.1762119 | 0.781668067 |
| homeostatic | 9dpa | 153.8222772 | 104.9985733 | 129.4104253 | -0.549507511 |
| homeostatic | 9dpa | 1043.42383 | 1123.302687 | 1083.363258 | 0.107963827 |
| homeostatic | 9dpa | 188.1257097 | 161.6986502 | 174.9121799 | -0.214737842 |
| homeostatic | 9dpa | 669.3735506 | 539.9737134 | 604.673632 | -0.309584651 |
| homeostatic | 9dpa | 66.152972 | 60.213463 | 63.1832175 | -0.135150581 |
| homeostatic | 9dpa | 80.86785348 | 26.45904228 | 53.66344788 | -1.61158021 |
| homeostatic | 9dpa | 1758.569055 | 1906.800189 | 1832.684622 | 0.116590328 |
| homeostatic | 9dpa | 60.8689205 | 57.29791609 | 59.0834183 | -0.102651369 |
| homeostatic | 9dpa | 45.32242615 | 93.05389643 | 69.18816129 | 1.037089141 |
| homeostatic | 9dpa | 1346.96718 | 1295.457711 | 1321.212445 | -0.056965976 |
| homeostatic | 9dpa | 82.39907598 | 74.9990428 | 78.69905939 | -0.146225803 |
| homeostatic | 9dpa | 96.26079923 | 108.1948066 | 102.2278029 | 0.169260091 |
| homeostatic | 9dpa | 96.39328467 | 78.37289709 | 87.38309088 | -0.296650053 |
| homeostatic | 9dpa | 34.50238854 | 42.19745057 | 38.34991956 | 0.2936504 |
| homeostatic | 9dpa | 37.10289047 | 46.30308839 | 41.70298943 | 0.323033989 |
| homeostatic | 9dpa | 72.236249 | 40.42984003 | 56.33304452 | -0.835914626 |
| homeostatic | 9dpa | 822.632215 | 870.0336411 | 846.3329281 | 0.079289012 |
| homeostatic | 9dpa | 536.3334649 | 563.6521344 | 549.9927997 | 0.068824525 |
| homeostatic | 9dpa | 66.35203773 | 32.09295271 | 49.22249522 | -1.046868546 |
| homeostatic | 9dpa | 59.86757245 | 24.08588426 | 41.97672835 | -1.311863886 |
| homeostatic | 9dpa | 3561.64744 | 3453.676138 | 3507.661789 | -0.043599968 |
| homeostatic | 9dpa | 50.596867 | 45.81625122 | 48.20655911 | -0.137647773 |
| homeostatic | 9dpa | 38.0976769 | 32.56355723 | 35.33061707 | -0.226117478 |
| homeostatic | 9dpa | 95.97776558 | 102.5295982 | 99.25368191 | 0.096530855 |
| homeostatic | 9dpa | 40.27750369 | 37.40085843 | 38.83918106 | -0.123434735 |
| homeostatic | 9dpa | 29.70216699 | 25.70889028 | 27.70552864 | -0.218329584 |
| homeostatic | 9dpa | 41.69066128 | 33.48719391 | 37.5889276 | -0.325173775 |

| | | | | | |
|---|---|---|---|---|---|
| homeostatic | 9dpa | 88.88269243 | 73.45751193 | 81.17010218 | -0.273431237 |
| homeostatic | 9dpa | 32.33688212 | 56.82538778 | 44.58113495 | 0.811958183 |
| homeostatic | 9dpa | 121.2747113 | 129.3879168 | 125.331314 | 0.085747885 |
| homeostatic | 9dpa | 48.72420921 | 19.7287771 | 34.22649316 | -1.303253168 |
| homeostatic | 9dpa | 372.9344509 | 240.3068456 | 306.6206482 | -0.633901913 |
| homeostatic | 9dpa | 19.72765402 | 29.57994052 | 24.65379727 | 0.580148835 |
| homeostatic | 9dpa | 16.36936851 | 49.94096326 | 33.15516588 | 1.609531448 |
| homeostatic | 9dpa | 61.19316171 | 66.25004555 | 63.72160363 | 0.124248137 |
| homeostatic | 9dpa | 1213.355305 | 1393.293811 | 1303.324558 | 0.199557659 |
| homeostatic | 9dpa | 390.6048037 | 426.174553 | 408.3896784 | 0.125493154 |
| homeostatic | 9dpa | 32.69005397 | 35.65523547 | 34.17264472 | 0.144013546 |
| homeostatic | 9dpa | 1186.565018 | 1219.454487 | 1203.009752 | 0.039859173 |
| homeostatic | 9dpa | 96.99577917 | 46.55356459 | 71.77467188 | -1.057518879 |
| homeostatic | 9dpa | 111.8132279 | 73.36858753 | 92.59090772 | -0.607694597 |
| homeostatic | 9dpa | 22.29756616 | 26.94003662 | 24.61880139 | 0.261729699 |
| homeostatic | 9dpa | 47.7654073 | 66.60227372 | 57.18384051 | 0.477220117 |
| homeostatic | 9dpa | 1653.91033 | 1720.521154 | 1687.215742 | 0.056708637 |
| homeostatic | 9dpa | 85.75238669 | 107.6444469 | 96.69841677 | 0.328587754 |
| homeostatic | 9dpa | 36.37516118 | 11.9290238 | 24.15209249 | -1.608933111 |
| homeostatic | 9dpa | 61.24947494 | 57.60250841 | 59.42599168 | -0.095137477 |
| homeostatic | 9dpa | 98.15788414 | 106.8317885 | 102.4948363 | 0.110830152 |
| homeostatic | 9dpa | 88.43724116 | 109.3357091 | 98.88647514 | 0.300418592 |
| homeostatic | 9dpa | 5807.316853 | 5472.170253 | 5639.743553 | -0.085761798 |
| homeostatic | 9dpa | 76.80995822 | 89.52416039 | 83.16705931 | 0.212471044 |
| homeostatic | 9dpa | 68.65862124 | 78.24444839 | 73.45153482 | 0.189719138 |
| homeostatic | 9dpa | 41.33433505 | 58.36999892 | 49.85216698 | 0.498441309 |
| homeostatic | 9dpa | 142.1844371 | 126.6501749 | 134.417306 | -0.160401705 |
| homeostatic | 9dpa | 192.3782803 | 222.4518082 | 207.4150442 | 0.208177914 |
| homeostatic | 9dpa | 434.7294877 | 449.9860884 | 442.3577881 | 0.047763233 |
| homeostatic | 9dpa | 184.2835863 | 196.7828376 | 190.5332119 | 0.097074908 |
| homeostatic | 9dpa | 937.5532282 | 998.9603443 | 968.2567863 | 0.090704687 |
| homeostatic | 9dpa | 28.84126833 | 71.67625454 | 50.25876143 | 1.312965337 |
| homeostatic | 9dpa | 47.96371404 | 44.12521641 | 46.04446523 | -0.108631985 |
| homeostatic | 9dpa | 17860.11191 | 16928.51095 | 17394.31143 | -0.077155641 |
| homeostatic | 9dpa | 45.39611546 | 36.4742604 | 40.93518793 | -0.314531651 |
| homeostatic | 9dpa | 73.73206041 | 51.29464308 | 62.51335174 | -0.526557796 |
| homeostatic | 9dpa | 335.6092791 | 323.8268093 | 329.7180442 | -0.054206173 |
| homeostatic | 9dpa | 6846.561797 | 7055.88217 | 6951.221984 | 0.043662643 |
| homeostatic | 9dpa | 11.54020849 | 24.0078296 | 17.77401905 | 1.054716959 |
| homeostatic | 9dpa | 37.22837956 | 33.00161864 | 35.1149991 | -0.190153555 |
| homeostatic | 9dpa | 60.55714054 | 29.87551086 | 45.2163257 | -1.019817312 |
| homeostatic | 9dpa | 31.31528306 | 21.082089 | 26.19868603 | -0.577742932 |
| homeostatic | 9dpa | 40.40567924 | 30.587122 | 35.49640062 | -0.392188424 |
| homeostatic | 9dpa | 88.46295013 | 95.40421031 | 91.93358022 | 0.108313322 |
| homeostatic | 9dpa | 21.15003651 | 27.22319698 | 24.18661675 | 0.355662014 |

| | | | | | |
|---|---|---|---|---|---|
| homeostatic | 9dpa | 78.10380951 | 62.65329324 | 70.37855138 | -0.3153917 |
| homeostatic | 9dpa | 34.74760217 | 48.53844598 | 41.64302407 | 0.475626537 |
| homeostatic | 9dpa | 258.4100786 | 220.9619127 | 239.6859956 | -0.223250456 |
| homeostatic | 9dpa | 83.36887799 | 89.03651521 | 86.2026966 | 0.082190965 |
| homeostatic | 9dpa | 74.0466589 | 49.93554237 | 61.99110063 | -0.564743802 |
| homeostatic | 9dpa | 97.8564848 | 65.87342894 | 81.86495687 | -0.571950418 |
| homeostatic | 9dpa | 24.68396839 | 61.5233389 | 43.10365365 | 1.317130454 |
| homeostatic | 9dpa | 51.5346886 | 47.37412461 | 49.4544066 | -0.125201508 |
| homeostatic | 9dpa | 617.0973371 | 679.7392315 | 648.4182843 | 0.141425915 |
| homeostatic | 9dpa | 43.23579206 | 17.26951226 | 30.25265216 | -1.325438059 |
| homeostatic | 9dpa | 53.09488485 | 47.20262652 | 50.14875568 | -0.158873258 |
| homeostatic | 9dpa | 25.86271447 | 28.88639246 | 27.37455346 | 0.145439782 |
| homeostatic | 9dpa | 320.5094405 | 353.4382391 | 336.9738398 | 0.141659214 |
| homeostatic | 9dpa | 244.9352703 | 225.9183939 | 235.4268321 | -0.112427233 |
| homeostatic | 9dpa | 142.9131459 | 80.08351244 | 111.4983292 | -0.835706576 |
| homeostatic | 9dpa | 85.14200279 | 41.66462077 | 63.40331178 | -1.031885949 |
| homeostatic | 9dpa | 646.8956909 | 617.0167815 | 631.9562362 | -0.066654283 |
| homeostatic | 9dpa | 415.5913124 | 434.2292477 | 424.91028 | 0.063144898 |
| homeostatic | 9dpa | 190.3980906 | 145.1314524 | 167.7647715 | -0.391024644 |
| homeostatic | 9dpa | 56.35959491 | 51.98631544 | 54.17295517 | -0.122945107 |
| homeostatic | 9dpa | 161.3091521 | 171.8413941 | 166.5752731 | 0.084417847 |
| homeostatic | 9dpa | 258.2913446 | 240.1543811 | 249.2228629 | -0.099496694 |
| homeostatic | 9dpa | 13.91068526 | 42.17112155 | 28.0409034 | 1.601029597 |
| homeostatic | 9dpa | 72.49907525 | 57.60141568 | 65.05024546 | -0.33622463 |
| homeostatic | 9dpa | 84.05543582 | 92.98766032 | 88.52154807 | 0.146958319 |
| homeostatic | 9dpa | 820.5834915 | 857.6876409 | 839.1355662 | 0.061791299 |
| homeostatic | 9dpa | 39.77102704 | 30.87688194 | 35.32395449 | -0.372881753 |
| homeostatic | 9dpa | 26.77477389 | 33.82150124 | 30.29813756 | 0.335953602 |
| homeostatic | 9dpa | 29.82152339 | 36.72922004 | 33.27537172 | 0.290805351 |
| homeostatic | 9dpa | 11.43257483 | 28.53371807 | 19.98314645 | 1.319506796 |
| homeostatic | 9dpa | 40.30036663 | 34.12844766 | 37.21440715 | -0.242178976 |
| homeostatic | 9dpa | 13.70310368 | 23.85745068 | 18.78027718 | 0.799369927 |
| homeostatic | 9dpa | 29.18324205 | 20.50961317 | 24.84642761 | -0.500869814 |
| homeostatic | 9dpa | 188.3436857 | 128.7833609 | 158.5635233 | -0.549365779 |
| homeostatic | 9dpa | 1146.26682 | 1188.751366 | 1167.509093 | 0.050956554 |
| homeostatic | 9dpa | 327.859587 | 299.0337709 | 313.446679 | -0.132048253 |
| homeostatic | 9dpa | 47.3350226 | 84.98980347 | 66.16241303 | 0.843784187 |
| homeostatic | 9dpa | 42.45520165 | 29.10816913 | 35.78168539 | -0.536422927 |
| homeostatic | 9dpa | 68.94035017 | 27.49510899 | 48.21772958 | -1.327482127 |
| homeostatic | 9dpa | 61.39857348 | 88.94846632 | 75.1735199 | 0.534649251 |
| homeostatic | 9dpa | 41.40567365 | 38.67570826 | 40.04069096 | -0.121369543 |
| homeostatic | 9dpa | 12878.20781 | 13404.61032 | 13141.40907 | 0.057826947 |
| homeostatic | 9dpa | 53.7859271 | 61.88383421 | 57.83488066 | 0.199387591 |
| homeostatic | 9dpa | 15.02354008 | 37.9467174 | 26.48512874 | 1.336882794 |
| homeostatic | 9dpa | 49.88317538 | 44.52868275 | 47.20592906 | -0.158545515 |

| | | | | | |
|---|---|---|---|---|---|
| homeostatic | 9dpa | 8.054768632 | 24.400307 | 16.22753781 | 1.59965728 |
| homeostatic | 9dpa | 58.8082921 | 45.7001306 | 52.25421135 | -0.363532341 |
| homeostatic | 9dpa | 18.26543316 | 55.27423241 | 36.76983279 | 1.59576059 |
| homeostatic | 9dpa | 377.6408994 | 405.9066489 | 391.7737741 | 0.106650692 |
| homeostatic | 9dpa | 18.18818723 | 44.33237742 | 31.26028233 | 1.285591803 |
| homeostatic | 9dpa | 98.48861651 | 83.73524528 | 91.11193089 | -0.229766053 |
| homeostatic | 9dpa | 25.97895917 | 52.89623271 | 39.43759594 | 1.024766846 |
| homeostatic | 9dpa | 29.83076649 | 14.84758003 | 22.33917326 | -1.006227865 |
| homeostatic | 9dpa | 150.9698705 | 124.9588026 | 137.9643365 | -0.27591878 |
| homeostatic | 9dpa | 150.9698705 | 124.9588026 | 137.9643365 | -0.27591878 |
| homeostatic | 9dpa | 91.09567407 | 110.512561 | 100.8041176 | 0.278742766 |
| homeostatic | 9dpa | 126.7715572 | 165.8381291 | 146.3048431 | 0.387421419 |
| homeostatic | 9dpa | 38.68299292 | 53.42084612 | 46.05191952 | 0.463200676 |
| homeostatic | 9dpa | 36.48301261 | 39.95233929 | 38.21767595 | 0.139240597 |
| homeostatic | 9dpa | 118.1114488 | 110.5285081 | 114.3199785 | -0.097365906 |
| homeostatic | 9dpa | 108.7178002 | 124.2527606 | 116.4852804 | 0.193735467 |
| homeostatic | 9dpa | 10.65308109 | 26.26983299 | 18.46145704 | 1.302532532 |
| homeostatic | 9dpa | 23.13241063 | 33.06244129 | 28.09742596 | 0.515074898 |
| homeostatic | 9dpa | 843.6083134 | 945.8041874 | 894.7062504 | 0.164067987 |
| homeostatic | 9dpa | 31.79915037 | 18.37893139 | 25.08904088 | -0.788270183 |
| homeostatic | 9dpa | 403.7529448 | 370.0298839 | 386.8914144 | -0.124490537 |
| homeostatic | 9dpa | 83.44250035 | 144.3188945 | 113.8806974 | 0.790375998 |
| homeostatic | 9dpa | 88.61826772 | 35.19763715 | 61.90795244 | -1.332559987 |
| homeostatic | 9dpa | 41.06394733 | 123.6602272 | 82.36208726 | 1.59059932 |
| homeostatic | 9dpa | 80.54768632 | 194.5468178 | 137.5472521 | 1.272133717 |
| homeostatic | 9dpa | 38.11777054 | 58.26816637 | 48.19296845 | 0.610540936 |
| homeostatic | 9dpa | 69.56509197 | 23.09662056 | 46.33085626 | -1.591137983 |
| homeostatic | 9dpa | 145.9206456 | 130.2089884 | 138.064817 | -0.161752639 |
| homeostatic | 9dpa | 68.42585098 | 47.4093626 | 57.91760679 | -0.530648929 |
| homeostatic | 9dpa | 87.13855608 | 75.37475441 | 81.25665525 | -0.213526304 |
| homeostatic | 9dpa | 461.5063679 | 416.0524921 | 438.77943 | -0.148250154 |
| homeostatic | 9dpa | 207.6799079 | 219.4417913 | 213.5608496 | 0.077200656 |
| homeostatic | 9dpa | 473.9032544 | 547.9521603 | 510.9277074 | 0.209794125 |
| homeostatic | 9dpa | 27.07083778 | 34.63656546 | 30.85370162 | 0.349352383 |
| homeostatic | 9dpa | 774.6537708 | 805.4256018 | 790.0396863 | 0.05848961 |
| homeostatic | 9dpa | 20.24198049 | 35.64525031 | 27.9436154 | 0.815260943 |
| homeostatic | 9dpa | 175.4141998 | 166.1549377 | 170.7845687 | -0.076635474 |
| homeostatic | 9dpa | 20.80316108 | 12.0119734 | 16.40756724 | -0.790674858 |
| homeostatic | 9dpa | 117.6091983 | 129.1772801 | 123.3932392 | 0.134967759 |
| homeostatic | 9dpa | 102.0338433 | 113.4878496 | 107.7608465 | 0.150664603 |
| homeostatic | 9dpa | 10.82942287 | 19.29369912 | 15.061561 | 0.830952815 |
| homeostatic | 9dpa | 174.7601962 | 181.9221461 | 178.3411711 | 0.059779764 |
| homeostatic | 9dpa | 334.0043577 | 167.2228073 | 250.6135825 | -0.998168021 |
| homeostatic | 9dpa | 16.36936851 | 49.27309689 | 32.8212327 | 1.590106556 |
| homeostatic | 9dpa | 40.01364174 | 50.6853963 | 45.34951902 | 0.338684362 |

| | | | | | |
|---|---|---|---|---|---|
| homeostatic | 9dpa | 42.92954029 | 55.37573347 | 49.15263688 | 0.373514419 |
| homeostatic | 9dpa | 37.63987371 | 18.68808522 | 28.16397946 | -1.00865199 |
| homeostatic | 9dpa | 18.88919749 | 37.79386079 | 28.34152914 | 1.002136163 |
| homeostatic | 9dpa | 135.3526009 | 127.7113839 | 131.5319924 | -0.07866651 |
| homeostatic | 9dpa | 99.58018434 | 84.83361058 | 92.20689746 | -0.227558808 |
| homeostatic | 9dpa | 42.47415229 | 49.78329815 | 46.12872522 | 0.222318338 |
| homeostatic | 9dpa | 382.5385496 | 395.5635966 | 389.0510731 | 0.04806962 |
| homeostatic | 9dpa | 34.98439296 | 22.92106331 | 28.95272813 | -0.611989773 |
| homeostatic | 9dpa | 183.0847736 | 210.6896824 | 196.887228 | 0.204832104 |
| homeostatic | 9dpa | 30.34409236 | 23.66816704 | 27.0061297 | -0.373036092 |
| homeostatic | 9dpa | 151.1720485 | 140.5756416 | 145.8738451 | -0.109596286 |
| homeostatic | 9dpa | 48.4491539 | 59.09577453 | 53.77246422 | 0.286058789 |
| homeostatic | 9dpa | 149.3262 | 126.3309302 | 137.8285651 | -0.243748572 |
| homeostatic | 9dpa | 97.76072743 | 84.5547625 | 91.15774497 | -0.217495462 |
| homeostatic | 9dpa | 105.1776993 | 110.1293174 | 107.6535084 | 0.062882311 |
| homeostatic | 9dpa | 139.6808272 | 125.4065948 | 132.543711 | -0.154152145 |
| homeostatic | 9dpa | 27.28228085 | 66.62228546 | 46.95228315 | 1.288050924 |
| homeostatic | 9dpa | 40.54224308 | 51.78774075 | 46.16499191 | 0.349602372 |
| homeostatic | 9dpa | 72.44233684 | 49.45504931 | 60.94869308 | -0.549654248 |
| homeostatic | 9dpa | 36.57892475 | 53.97545812 | 45.27719143 | 0.561458976 |
| homeostatic | 9dpa | 183.5401771 | 122.9178115 | 153.2289943 | -0.578242763 |
| homeostatic | 9dpa | 142.7235467 | 123.1218586 | 132.9227027 | -0.210957282 |
| homeostatic | 9dpa | 38.41908186 | 30.41324987 | 34.41616587 | -0.327986808 |
| homeostatic | 9dpa | 296.8551904 | 231.3228821 | 264.0890362 | -0.359912327 |
| homeostatic | 9dpa | 150.1644895 | 157.9318917 | 154.0481906 | 0.068648823 |
| homeostatic | 9dpa | 157.6080012 | 142.6119556 | 150.1099784 | -0.139161473 |
| homeostatic | 9dpa | 127.24936 | 251.0972534 | 189.1733067 | 0.98045371 |
| homeostatic | 9dpa | 258.1578244 | 267.9095068 | 263.0336656 | 0.05748094 |
| homeostatic | 9dpa | 46.41454873 | 55.17461204 | 50.79458038 | 0.252853837 |
| homeostatic | 9dpa | 43.20371669 | 38.94032075 | 41.07201872 | -0.138279315 |
| homeostatic | 9dpa | 12.70818444 | 25.88840082 | 19.29829263 | 1.025379175 |
| homeostatic | 9dpa | 88.74662745 | 43.32022786 | 66.03342765 | -1.034061771 |
| homeostatic | 9dpa | 41.62123663 | 60.67002108 | 51.14562885 | 0.542359994 |
| homeostatic | 9dpa | 46.04384454 | 39.42575499 | 42.73479977 | -0.230900729 |
| homeostatic | 9dpa | 75.39481798 | 69.08489781 | 72.2398579 | -0.136598898 |
| homeostatic | 9dpa | 53.51149448 | 26.14915939 | 39.83032694 | -1.034764324 |
| homeostatic | 9dpa | 42.55882516 | 35.22390209 | 38.89136362 | -0.278049851 |
| homeostatic | 9dpa | 3595.021493 | 3250.830517 | 3422.926005 | -0.145460958 |
| homeostatic | 9dpa | 73.72166253 | 36.14310459 | 54.93238356 | -1.027339651 |
| homeostatic | 9dpa | 326.6058577 | 308.2380279 | 317.4219428 | -0.083721388 |
| homeostatic | 9dpa | 31.35021851 | 18.09458977 | 24.72240414 | -0.79488105 |
| homeostatic | 9dpa | 29.95081606 | 23.75307565 | 26.85194585 | -0.346702806 |
| homeostatic | 9dpa | 81.33566591 | 73.2169512 | 77.27630856 | -0.15077096 |
| homeostatic | 9dpa | 80.95539312 | 72.32147963 | 76.63843638 | -0.152440222 |
| homeostatic | 9dpa | 242.0162281 | 278.2930487 | 260.1546384 | 0.199129915 |

| | | | | | |
|---|---|---|---|---|---|
| homeostatic | 9dpa | 375981.1432 | 315165.8661 | 345573.5046 | -0.25455266 |
| homeostatic | 9dpa | 170.2312038 | 95.82033072 | 133.0257672 | -0.828417858 |
| homeostatic | 9dpa | 308.8137223 | 283.377439 | 296.0955806 | -0.123369942 |
| homeostatic | 9dpa | 78.72267189 | 73.03323818 | 75.87795504 | -0.102950349 |
| homeostatic | 9dpa | 44.84261355 | 41.85612738 | 43.34937046 | -0.105705286 |
| homeostatic | 9dpa | 55.26920357 | 22.30866919 | 38.78893638 | -1.311464357 |
| homeostatic | 9dpa | 59.04330925 | 84.26789207 | 71.65560066 | 0.515075125 |
| homeostatic | 9dpa | 37.15536297 | 30.4982292 | 33.82679609 | -0.291712276 |
| homeostatic | 9dpa | 35.96034973 | 17.84924201 | 26.90479587 | -1.013887592 |
| homeostatic | 9dpa | 33.28952605 | 16.67007937 | 24.97980271 | -0.995086874 |
| homeostatic | 9dpa | 1142.096642 | 1082.940443 | 1112.518542 | -0.075826137 |
| homeostatic | 9dpa | 93.97997418 | 99.28315786 | 96.63156602 | 0.078915882 |
| homeostatic | 9dpa | 36.38091873 | 30.81329457 | 33.59710665 | -0.251975466 |
| homeostatic | 9dpa | 75.7723572 | 67.4300831 | 71.60122015 | -0.164262863 |
| homeostatic | 9dpa | 358.2751522 | 399.4732293 | 378.8741907 | 0.155227742 |
| homeostatic | 9dpa | 624.2019412 | 655.3407261 | 639.7713337 | 0.069880622 |
| homeostatic | 9dpa | 38.0437168 | 32.81747122 | 35.43059401 | -0.205463836 |
| homeostatic | 9dpa | 36.65886456 | 43.48923994 | 40.07405225 | 0.232042798 |
| homeostatic | 9dpa | 347.3038821 | 333.4139779 | 340.35893 | -0.057675508 |
| homeostatic | 9dpa | 23.82236187 | 27.80781866 | 25.81509026 | 0.23788115 |
| homeostatic | 9dpa | 41.55717902 | 62.14712344 | 51.85215123 | 0.578576189 |
| homeostatic | 9dpa | 46.30474385 | 58.59499414 | 52.449869 | 0.337011931 |
| homeostatic | 9dpa | 70.40575578 | 83.08027071 | 76.74301325 | 0.233353281 |
| homeostatic | 9dpa | 509.6607149 | 428.8462633 | 469.2534891 | -0.249978257 |
| homeostatic | 9dpa | 57.68709323 | 64.83785135 | 61.26247229 | 0.172095105 |
| homeostatic | 9dpa | 34.06945485 | 26.11345671 | 30.09145578 | -0.395553654 |
| homeostatic | 9dpa | 81.42427228 | 40.06625361 | 60.74526294 | -1.021369982 |
| homeostatic | 9dpa | 52.10591578 | 106.189025 | 79.14747041 | 1.02667178 |
| homeostatic | 9dpa | 282.937741 | 297.1108521 | 290.0242965 | 0.072447185 |
| homeostatic | 9dpa | 36.42312752 | 21.12268457 | 28.77290604 | -0.785064038 |
| homeostatic | 9dpa | 139.0474148 | 132.0359427 | 135.5416787 | -0.075436193 |
| homeostatic | 9dpa | 23.24047541 | 11.42196072 | 17.33121807 | -1.026215262 |
| homeostatic | 9dpa | 39.59065891 | 34.88264197 | 37.23665044 | -0.177562211 |
| homeostatic | 9dpa | 141.1494211 | 94.60661925 | 117.8780202 | -0.579088698 |
| homeostatic | 9dpa | 140.4199622 | 115.952729 | 128.1863456 | -0.276885491 |
| homeostatic | 9dpa | 30.36903622 | 26.5246353 | 28.44683576 | -0.185925104 |
| homeostatic | 9dpa | 1545.736204 | 2580.919031 | 2063.327618 | 0.739557674 |
| homeostatic | 9dpa | 38.01679659 | 67.58868228 | 52.80273944 | 0.829572465 |
| homeostatic | 9dpa | 10.16298089 | 20.61131404 | 15.38714746 | 1.017085669 |
| homeostatic | 9dpa | 25.46346213 | 62.0320812 | 43.74777166 | 1.284356494 |
| homeostatic | 9dpa | 16.97103601 | 41.24923023 | 29.11013312 | 1.281986596 |
| homeostatic | 9dpa | 87.73137641 | 63.51106625 | 75.62122133 | -0.468976177 |
| homeostatic | 9dpa | 299.5437238 | 327.8523128 | 313.6980183 | 0.129534009 |
| homeostatic | 9dpa | 122.6809273 | 137.2625792 | 129.9717532 | 0.159491095 |
| homeostatic | 9dpa | 56.6598069 | 43.6686318 | 50.16421935 | -0.378435382 |

| | | | | | |
|---|---|---|---|---|---|
| homeostatic | 9dpa | 193.2783404 | 129.6203702 | 161.4493553 | -0.576553081 |
| homeostatic | 9dpa | 30.08799769 | 26.42503464 | 28.25651617 | -0.174921944 |
| homeostatic | 9dpa | 29.27844708 | 34.70738809 | 31.99291759 | 0.240939562 |
| homeostatic | 9dpa | 29.54663544 | 9.898551667 | 19.72259356 | -1.578682115 |
| homeostatic | 9dpa | 114.870727 | 133.0061629 | 123.938445 | 0.209717041 |
| homeostatic | 9dpa | 73.63605591 | 30.06841289 | 51.8522344 | -1.29099612 |
| homeostatic | 9dpa | 13680.51841 | 12815.99323 | 13248.25582 | -0.094203234 |
| homeostatic | 9dpa | 88.24275065 | 78.93659522 | 83.58967294 | -0.151531885 |
| homeostatic | 9dpa | 57.97742012 | 33.63069352 | 45.80405682 | -0.784839529 |
| homeostatic | 9dpa | 29.05820799 | 40.32615134 | 34.69217966 | 0.466407473 |
| homeostatic | 9dpa | 53.79355681 | 69.91113184 | 61.85234432 | 0.378046148 |
| homeostatic | 9dpa | 112.6642968 | 104.8971504 | 108.7807236 | -0.092067218 |
| homeostatic | 9dpa | 277.5055885 | 293.036053 | 285.2708207 | 0.07410521 |
| homeostatic | 9dpa | 17.14886225 | 41.84906097 | 29.49896161 | 1.28746568 |
| homeostatic | 9dpa | 43.9671811 | 22.00947563 | 32.98832837 | -0.995907481 |
| homeostatic | 9dpa | 22.1741442 | 28.14564696 | 25.15989558 | 0.331712586 |
| homeostatic | 9dpa | 199.2007024 | 183.5118526 | 191.3562775 | -0.118409304 |
| homeostatic | 9dpa | 18.55300442 | 6.177763887 | 12.36538415 | -1.579957248 |
| homeostatic | 9dpa | 393.8513645 | 328.2437509 | 361.0475577 | -0.262811335 |
| homeostatic | 9dpa | 31.28664612 | 12.80496556 | 22.04580584 | -1.287196884 |
| homeostatic | 9dpa | 9.737479679 | 29.05279733 | 19.3951385 | 1.577097143 |
| homeostatic | 9dpa | 101.5345951 | 149.6411677 | 125.5878814 | 0.55867731 |
| homeostatic | 9dpa | 18.49821221 | 7.28377356 | 12.89099289 | -1.34509353 |
| homeostatic | 9dpa | 33.50533782 | 20.10601839 | 26.8056781 | -0.73716294 |
| homeostatic | 9dpa | 41.65916346 | 52.88615558 | 47.27265952 | 0.340781122 |
| homeostatic | 9dpa | 67.77848029 | 45.38915669 | 56.58381849 | -0.577721002 |
| homeostatic | 9dpa | 71.76746013 | 61.20577405 | 66.48661709 | -0.229243433 |
| homeostatic | 9dpa | 71.09366163 | 171.1350865 | 121.1143741 | 1.267343148 |
| homeostatic | 9dpa | 193.410499 | 212.6660853 | 203.0382921 | 0.137953617 |
| homeostatic | 9dpa | 147.2654992 | 121.1307136 | 134.1981064 | -0.282368073 |
| homeostatic | 9dpa | 31.92931323 | 21.48708177 | 26.7081975 | -0.578463609 |
| homeostatic | 9dpa | 404.7236335 | 381.9519315 | 393.3377825 | -0.081676895 |
| homeostatic | 9dpa | 117.6051256 | 107.8814507 | 112.7432881 | -0.121138549 |
| homeostatic | 9dpa | 30.11899322 | 61.12176692 | 45.62038007 | 1.022363322 |
| homeostatic | 9dpa | 83.90643199 | 48.96262623 | 66.43452911 | -0.778156963 |
| homeostatic | 9dpa | 138.576732 | 111.4132345 | 124.9949832 | -0.312511052 |
| homeostatic | 9dpa | 81.91114657 | 75.57760286 | 78.74437472 | -0.124920124 |
| homeostatic | 9dpa | 11498.45213 | 12081.17875 | 11789.81544 | 0.071503621 |
| homeostatic | 9dpa | 190.6310437 | 151.3818634 | 171.0064536 | -0.332694011 |
| homeostatic | 9dpa | 171.4402291 | 144.9357414 | 158.1879852 | -0.240960963 |
| homeostatic | 9dpa | 12.85345297 | 38.28435707 | 25.56890502 | 1.573131237 |
| homeostatic | 9dpa | 585.5740876 | 602.2332101 | 593.9036488 | 0.041922954 |
| homeostatic | 9dpa | 11.12854821 | 27.30332509 | 19.21593665 | 1.295650479 |
| homeostatic | 9dpa | 113.3708304 | 142.5219749 | 127.9464026 | 0.330807635 |
| homeostatic | 9dpa | 32.87588176 | 16.58393359 | 24.72990767 | -0.985041762 |

| | | | | | |
|---|---|---|---|---|---|
| homeostatic | 9dpa | 108.9330112 | 104.3473755 | 106.6401934 | -0.073447785 |
| homeostatic | 9dpa | 71.01875123 | 64.932699 | 67.97572511 | -0.137185246 |
| homeostatic | 9dpa | 40.46035677 | 23.6713222 | 32.06583948 | -0.77350695 |
| homeostatic | 9dpa | 8.054768632 | 23.98180076 | 16.0182847 | 1.573449426 |
| homeostatic | 9dpa | 48.17864296 | 55.84944449 | 52.01404372 | 0.218225676 |
| homeostatic | 9dpa | 56.55097148 | 67.84018974 | 62.19558061 | 0.266767855 |
| homeostatic | 9dpa | 134.4854616 | 170.6958417 | 152.5906516 | 0.343859423 |
| homeostatic | 9dpa | 51.11188769 | 47.06998834 | 49.09093802 | -0.115065061 |
| homeostatic | 9dpa | 68.48996739 | 46.79609133 | 57.64302936 | -0.550945488 |
| homeostatic | 9dpa | 9.98403577 | 29.64201152 | 19.81302365 | 1.571501916 |
| homeostatic | 9dpa | 35.0880781 | 11.81207244 | 23.45007527 | -1.570381286 |
| homeostatic | 9dpa | 35.0880781 | 11.81207244 | 23.45007527 | -1.570381286 |
| homeostatic | 9dpa | 52.66729491 | 92.11247997 | 72.38988744 | 0.80626109 |
| homeostatic | 9dpa | 9.094093617 | 27.03275041 | 18.06342201 | 1.571478325 |
| homeostatic | 9dpa | 28.63937625 | 9.644742649 | 19.14205945 | -1.570867078 |
| homeostatic | 9dpa | 24.6827551 | 73.12761853 | 48.90518681 | 1.567492133 |
| homeostatic | 9dpa | 24.6827551 | 73.12761853 | 48.90518681 | 1.567492133 |
| homeostatic | 9dpa | 51.92692704 | 25.52494856 | 38.7259378 | -1.025162344 |
| homeostatic | 9dpa | 33.86166646 | 16.72767261 | 25.29466953 | -1.020683363 |
| homeostatic | 9dpa | 62.9869827 | 74.98925239 | 68.98811755 | 0.250660986 |
| homeostatic | 9dpa | 122.5903422 | 71.09102016 | 96.84068118 | -0.785761841 |
| homeostatic | 9dpa | 93.41543939 | 38.39001447 | 65.90272693 | -1.282143901 |
| homeostatic | 9dpa | 223.5106387 | 191.7455904 | 207.6281146 | -0.22328654 |
| homeostatic | 9dpa | 27.89652228 | 22.76162352 | 25.3290729 | -0.294898916 |
| homeostatic | 9dpa | 30.96719209 | 62.1987993 | 46.58299569 | 1.00712533 |
| homeostatic | 9dpa | 39.54226098 | 16.10343941 | 27.82285019 | -1.293595187 |
| homeostatic | 9dpa | 216.3326208 | 256.1896187 | 236.2611197 | 0.244739172 |
| homeostatic | 9dpa | 306.3901982 | 278.5264409 | 292.4583195 | -0.141186776 |
| homeostatic | 9dpa | 6.933358174 | 20.57530116 | 13.75432967 | 1.570758215 |
| homeostatic | 9dpa | 154.8874993 | 89.74136461 | 122.3144319 | -0.786558592 |
| homeostatic | 9dpa | 274.0044308 | 293.7444542 | 283.8744425 | 0.098991907 |
| homeostatic | 9dpa | 60.404208 | 40.51568321 | 50.4599456 | -0.573173541 |
| homeostatic | 9dpa | 193.4831385 | 214.2022479 | 203.8426932 | 0.146013427 |
| homeostatic | 9dpa | 13.15804078 | 26.56693357 | 19.86248718 | 1.013811805 |
| homeostatic | 9dpa | 24.16820626 | 58.85089556 | 41.50955091 | 1.283054921 |
| homeostatic | 9dpa | 61.95942604 | 36.73055253 | 49.34498928 | -0.753884745 |
| homeostatic | 9dpa | 228.9608913 | 219.5770008 | 224.268946 | -0.056457123 |
| homeostatic | 9dpa | 57.89745582 | 33.13328598 | 45.5153709 | -0.801137207 |
| homeostatic | 9dpa | 70.81049838 | 63.08226882 | 66.9463836 | -0.171337983 |
| homeostatic | 9dpa | 92.17796714 | 111.2173867 | 101.6976769 | 0.271714994 |
| homeostatic | 9dpa | 28.44824489 | 23.01284321 | 25.73054405 | -0.317762342 |
| homeostatic | 9dpa | 18.15648177 | 30.86826735 | 24.51237456 | 0.761587263 |
| homeostatic | 9dpa | 763.4627315 | 696.0097308 | 729.7362312 | -0.132089706 |
| homeostatic | 9dpa | 549.7619504 | 599.7088481 | 574.7353992 | 0.123807424 |
| homeostatic | 9dpa | 51.46150193 | 39.79141638 | 45.62645916 | -0.376417619 |

| | | | | | |
|---|---|---|---|---|---|
| homeostatic | 9dpa | 79.93120337 | 87.83993039 | 83.88556688 | 0.127997445 |
| homeostatic | 9dpa | 54.21798189 | 38.3805412 | 46.29926155 | -0.499658887 |
| homeostatic | 9dpa | 370.0978734 | 402.2507565 | 386.174315 | 0.119143842 |
| homeostatic | 9dpa | 240.1171632 | 161.4558734 | 200.7865183 | -0.572976488 |
| homeostatic | 9dpa | 11.95145627 | 35.39786305 | 23.67465966 | 1.5649401 |
| homeostatic | 9dpa | 333.9289643 | 313.3603321 | 323.6446482 | -0.093900749 |
| homeostatic | 9dpa | 90.60862241 | 75.18349394 | 82.89605818 | -0.267581396 |
| homeostatic | 9dpa | 31.77712042 | 24.18073402 | 27.97892722 | -0.383431961 |
| homeostatic | 9dpa | 838.2355074 | 880.8045736 | 859.5200405 | 0.070251597 |
| homeostatic | 9dpa | 33.05123882 | 68.9306179 | 50.99092836 | 1.059903192 |
| homeostatic | 9dpa | 33.05123882 | 68.9306179 | 50.99092836 | 1.059903192 |
| homeostatic | 9dpa | 33.05123882 | 68.9306179 | 50.99092836 | 1.059903192 |
| homeostatic | 9dpa | 52.64687174 | 49.12672272 | 50.88679723 | -0.097156296 |
| homeostatic | 9dpa | 22.01107281 | 53.23122615 | 37.62114948 | 1.273705013 |
| homeostatic | 9dpa | 368.1690626 | 396.385626 | 382.2773443 | 0.105790666 |
| homeostatic | 9dpa | 90.47549485 | 84.56935965 | 87.52242725 | -0.093521295 |
| homeostatic | 9dpa | 31.90732967 | 27.03699124 | 29.47216045 | -0.248565765 |
| homeostatic | 9dpa | 184.7054801 | 174.7419686 | 179.7237243 | -0.085379394 |
| homeostatic | 9dpa | 26.79039893 | 17.68464763 | 22.23752328 | -0.594768237 |
| homeostatic | 9dpa | 8.834262371 | 26.14890079 | 17.49158158 | 1.564523263 |
| homeostatic | 9dpa | 90.55440457 | 113.1713048 | 101.8628547 | 0.320969279 |
| homeostatic | 9dpa | 25.28013049 | 28.76069336 | 27.02041192 | 0.183812814 |
| homeostatic | 9dpa | 67.31022402 | 61.97535965 | 64.64279183 | -0.125826759 |
| homeostatic | 9dpa | 351.7492339 | 315.5205779 | 333.6349059 | -0.153653286 |
| homeostatic | 9dpa | 683.5116266 | 708.9403807 | 696.2260037 | 0.054631418 |
| homeostatic | 9dpa | 338.1922386 | 363.0182182 | 350.6052284 | 0.102334463 |
| homeostatic | 9dpa | 11.72595709 | 34.65807861 | 23.19201785 | 1.562566416 |
| homeostatic | 9dpa | 48.77641604 | 60.26356857 | 54.5199923 | 0.301357882 |
| homeostatic | 9dpa | 80.98308295 | 140.8780215 | 110.9305522 | 0.798234082 |
| homeostatic | 9dpa | 79.89492297 | 104.6417907 | 92.26835682 | 0.392836585 |
| homeostatic | 9dpa | 39.88339375 | 19.97871055 | 29.93105215 | -0.999618171 |
| homeostatic | 9dpa | 412.246692 | 463.1816232 | 437.7141576 | 0.168621964 |
| homeostatic | 9dpa | 251.9605558 | 273.3409558 | 262.6507558 | 0.11971171 |
| homeostatic | 9dpa | 49.61870443 | 24.31092967 | 36.96481705 | -1.026854694 |
| homeostatic | 9dpa | 33.97699958 | 27.89464667 | 30.93582313 | -0.268807402 |
| homeostatic | 9dpa | 25.68843458 | 37.24417437 | 31.46630447 | 0.534503083 |
| homeostatic | 9dpa | 41.69460798 | 52.03501272 | 46.86481035 | 0.313012607 |
| homeostatic | 9dpa | 207.0759755 | 194.4664641 | 200.7712198 | -0.087703017 |
| homeostatic | 9dpa | 38.1173771 | 28.19886202 | 33.15811956 | -0.447022712 |
| homeostatic | 9dpa | 9.470965344 | 27.98832138 | 18.72964336 | 1.56179478 |
| homeostatic | 9dpa | 22.86514967 | 45.65577883 | 34.26046425 | 0.9981066 |
| homeostatic | 9dpa | 58.89721086 | 29.1069229 | 44.00206688 | -1.015635093 |
| homeostatic | 9dpa | 107.0148609 | 112.4026674 | 109.7087641 | 0.067867351 |
| homeostatic | 9dpa | 776.1514519 | 746.3989278 | 761.2751898 | -0.055574515 |
| homeostatic | 9dpa | 10.29390709 | 25.113735 | 17.70382105 | 1.287808682 |

| | | | | | |
|---|---|---|---|---|---|
| homeostatic | 9dpa | 371.3142176 | 418.2244484 | 394.769333 | 0.172787488 |
| homeostatic | 9dpa | 939.8324922 | 887.7474936 | 913.7899929 | -0.082090405 |
| homeostatic | 9dpa | 103.806336 | 114.2170254 | 109.0116807 | 0.13348532 |
| homeostatic | 9dpa | 112.6764547 | 147.31328 | 129.9948673 | 0.385817072 |
| homeostatic | 9dpa | 2224.593612 | 2327.857178 | 2276.225395 | 0.065771048 |
| homeostatic | 9dpa | 71.25065195 | 89.34886632 | 80.29975914 | 0.32941676 |
| homeostatic | 9dpa | 176.0967593 | 161.6932031 | 168.8949812 | -0.129795765 |
| homeostatic | 9dpa | 60.58237722 | 47.63290676 | 54.10764199 | -0.351166921 |
| homeostatic | 9dpa | 129.5862752 | 146.5231875 | 138.0547314 | 0.175968717 |
| homeostatic | 9dpa | 3578.501233 | 3703.264459 | 3640.882846 | 0.049418224 |
| homeostatic | 9dpa | 47.28061308 | 43.65424341 | 45.46742825 | -0.117056127 |
| homeostatic | 9dpa | 8.314599878 | 24.52364042 | 16.41912015 | 1.559883862 |
| homeostatic | 9dpa | 256.9724127 | 269.8868356 | 263.4296241 | 0.064538257 |
| homeostatic | 9dpa | 38.10335892 | 33.9639882 | 36.03367356 | -0.175450497 |
| homeostatic | 9dpa | 187.8776645 | 216.1203615 | 201.999013 | 0.202609043 |
| homeostatic | 9dpa | 21.1162549 | 35.42840658 | 28.27233074 | 0.745323025 |
| homeostatic | 9dpa | 89.0955861 | 44.04382058 | 66.56970334 | -1.016141888 |
| homeostatic | 9dpa | 134.7644795 | 128.8671919 | 131.8158357 | -0.067623225 |
| homeostatic | 9dpa | 79.10039779 | 53.43087423 | 66.26563601 | -0.566665074 |
| homeostatic | 9dpa | 131.2945372 | 138.688461 | 134.9914991 | 0.070628575 |
| homeostatic | 9dpa | 2834.946904 | 2735.933828 | 2785.440366 | -0.051247062 |
| homeostatic | 9dpa | 36.92203341 | 25.41442063 | 31.16822702 | -0.542425551 |
| homeostatic | 9dpa | 48.90844462 | 43.76976724 | 46.33910593 | -0.171639426 |
| homeostatic | 9dpa | 26.09895286 | 43.23363625 | 34.66629456 | 0.7291563 |
| homeostatic | 9dpa | 21.99473752 | 13.08776618 | 17.54125185 | -0.755479486 |
| homeostatic | 9dpa | 35.21639207 | 17.69895365 | 26.45767286 | -0.989957748 |
| homeostatic | 9dpa | 33.42333835 | 38.87323407 | 36.14828621 | 0.212050721 |
| homeostatic | 9dpa | 48.64344155 | 16.52969256 | 32.58656706 | -1.554655479 |
| homeostatic | 9dpa | 50.78077801 | 44.54202266 | 47.66140033 | -0.189573776 |
| homeostatic | 9dpa | 68.26087887 | 46.76141152 | 57.5111452 | -0.543073598 |
| homeostatic | 9dpa | 25.66592446 | 51.20623967 | 38.43608206 | 0.995869343 |
| homeostatic | 9dpa | 33.87386549 | 37.53681046 | 35.70533797 | 0.143052921 |
| homeostatic | 9dpa | 223.448169 | 279.9473768 | 251.6977729 | 0.325469397 |
| homeostatic | 9dpa | 324.5634699 | 335.6202247 | 330.0918473 | 0.045040745 |
| homeostatic | 9dpa | 71.72077384 | 35.65515969 | 53.68796677 | -1.008813712 |
| homeostatic | 9dpa | 285.9051653 | 298.8230377 | 292.3641015 | 0.062278841 |
| homeostatic | 9dpa | 395.0303194 | 454.9248586 | 424.977589 | 0.205650943 |
| homeostatic | 9dpa | 13.91068526 | 40.85727519 | 27.38398022 | 1.554403541 |
| homeostatic | 9dpa | 125.387518 | 72.83129756 | 99.10940777 | -0.783919142 |
| homeostatic | 9dpa | 8.597364135 | 25.25325478 | 16.92530946 | 1.556044499 |
| homeostatic | 9dpa | 32.90935788 | 29.9300454 | 31.41970164 | -0.136941615 |
| homeostatic | 9dpa | 64.48477967 | 73.23243991 | 68.85860979 | 0.18981919 |
| homeostatic | 9dpa | 59.26376129 | 51.24732837 | 55.25554483 | -0.20112875 |
| homeostatic | 9dpa | 92.80318946 | 54.86923494 | 73.8362122 | -0.757531587 |
| homeostatic | 9dpa | 108.945999 | 102.2465992 | 105.5962991 | -0.103055396 |

| | | | | | |
|---|---|---|---|---|---|
| homeostatic | 9dpa | 14.18889896 | 41.62198332 | 27.90544114 | 1.552650409 |
| homeostatic | 9dpa | 54.73934137 | 108.5560219 | 81.64768165 | 0.987630723 |
| homeostatic | 9dpa | 19.41247341 | 25.66661478 | 22.5395441 | 0.396990849 |
| homeostatic | 9dpa | 32.02804232 | 13.05076213 | 22.53940222 | -1.293719641 |
| homeostatic | 9dpa | 78.02917069 | 45.55344288 | 61.79130679 | -0.776435281 |
| homeostatic | 9dpa | 2499.507907 | 2622.195147 | 2560.851527 | 0.069693667 |
| homeostatic | 9dpa | 38.74924823 | 57.44897111 | 48.09910967 | 0.567220184 |
| homeostatic | 9dpa | 143.2377783 | 153.5808883 | 148.4093333 | 0.101857752 |
| homeostatic | 9dpa | 17.49550226 | 51.26439441 | 34.37994833 | 1.550727381 |
| homeostatic | 9dpa | 37.07038738 | 28.59438198 | 32.83238468 | -0.378715097 |
| homeostatic | 9dpa | 359.5902043 | 369.6408377 | 364.615521 | 0.045235486 |
| homeostatic | 9dpa | 35.97248859 | 39.48808242 | 37.73028551 | 0.125055964 |
| homeostatic | 9dpa | 75.72172923 | 129.4585539 | 102.5901416 | 0.773972991 |
| homeostatic | 9dpa | 677.6014731 | 1146.464409 | 912.0329408 | 0.758735407 |
| homeostatic | 9dpa | 21.54018051 | 36.53531899 | 29.03774975 | 0.762326 |
| homeostatic | 9dpa | 40.85134252 | 17.0047092 | 28.92802586 | -1.26362618 |
| homeostatic | 9dpa | 20.61697612 | 25.6314587 | 23.12421741 | 0.308892834 |
| homeostatic | 9dpa | 24.51395258 | 19.19619638 | 21.85507448 | -0.349738963 |
| homeostatic | 9dpa | 9.152032789 | 26.81955524 | 17.98579401 | 1.552823441 |
| homeostatic | 9dpa | 48.41967311 | 29.73756329 | 39.0786182 | -0.705071254 |
| homeostatic | 9dpa | 38.64823891 | 13.19806889 | 25.9231539 | -1.550870825 |
| homeostatic | 9dpa | 248.5192648 | 241.1036785 | 244.8114716 | -0.041745641 |
| homeostatic | 9dpa | 20.63110875 | 15.8447301 | 18.23791943 | -0.38006615 |
| homeostatic | 9dpa | 28.25920509 | 24.50606632 | 26.3826357 | -0.221507109 |
| homeostatic | 9dpa | 1214.3435 | 1180.561461 | 1197.452481 | -0.03972441 |
| homeostatic | 9dpa | 13.06197409 | 26.61587473 | 19.83892441 | 1.026415151 |
| homeostatic | 9dpa | 10.00602022 | 24.52641561 | 17.26621792 | 1.296025726 |
| homeostatic | 9dpa | 32.12900578 | 36.17182089 | 34.15041333 | 0.178872622 |
| homeostatic | 9dpa | 36.44599537 | 87.52954285 | 61.98776911 | 1.264310022 |
| homeostatic | 9dpa | 21.15594096 | 7.179563436 | 14.1677522 | -1.553423463 |
| homeostatic | 9dpa | 57.80247086 | 39.99852943 | 48.90050014 | -0.533293964 |
| homeostatic | 9dpa | 53.44287273 | 64.93197859 | 59.18742566 | 0.276521591 |
| homeostatic | 9dpa | 114.4414127 | 65.39652101 | 89.91896687 | -0.80830804 |
| homeostatic | 9dpa | 82.09458573 | 40.62710219 | 61.36084396 | -1.015346315 |
| homeostatic | 9dpa | 57.69904421 | 44.10719532 | 50.90311977 | -0.384940317 |
| homeostatic | 9dpa | 291.5532082 | 306.3538092 | 298.9535087 | 0.076454977 |
| homeostatic | 9dpa | 31.26497947 | 25.59443811 | 28.42970879 | -0.273157325 |
| homeostatic | 9dpa | 50.79167766 | 57.82562795 | 54.30865281 | 0.179448943 |
| homeostatic | 9dpa | 740.3669162 | 704.4122382 | 722.3895772 | -0.071695628 |
| homeostatic | 9dpa | 116.2529659 | 108.7179069 | 112.4854364 | -0.097142767 |
| homeostatic | 9dpa | 95.49821461 | 64.53937864 | 80.01879662 | -0.567118697 |
| homeostatic | 9dpa | 15.25403687 | 31.41007488 | 23.33205587 | 1.040532897 |
| homeostatic | 9dpa | 122.60195 | 72.61278728 | 97.60736866 | -0.754520555 |
| homeostatic | 9dpa | 32.43817675 | 28.38995134 | 30.41406405 | -0.196363582 |
| homeostatic | 9dpa | 496.7723595 | 528.2218602 | 512.4971098 | 0.088411324 |

| | | | | | |
|---|---|---|---|---|---|
| homeostatic | 9dpa | 85.97675889 | 29.44184598 | 57.70930244 | -1.546369167 |
| homeostatic | 9dpa | 79.68609242 | 85.56384456 | 82.62496849 | 0.106082157 |
| homeostatic | 9dpa | 31.54149112 | 21.96851622 | 26.75500367 | -0.516629203 |
| homeostatic | 9dpa | 80.35643518 | 87.16103508 | 83.75873513 | 0.117635905 |
| homeostatic | 9dpa | 64.17408961 | 76.91488337 | 70.54448649 | 0.259584328 |
| homeostatic | 9dpa | 263.0022941 | 209.7606809 | 236.3814875 | -0.323737502 |
| homeostatic | 9dpa | 8.902838564 | 22.12077928 | 15.51180892 | 1.313372521 |
| homeostatic | 9dpa | 22.53531012 | 54.09140855 | 38.31335933 | 1.263790439 |
| homeostatic | 9dpa | 20.44570815 | 39.95432176 | 30.20001496 | 0.96778777 |
| homeostatic | 9dpa | 60.29752234 | 39.6190895 | 49.95830592 | -0.604298181 |
| homeostatic | 9dpa | 489.8167029 | 469.5690207 | 479.6928618 | -0.059333217 |
| homeostatic | 9dpa | 60.46701214 | 53.50517529 | 56.98609372 | -0.173438454 |
| homeostatic | 9dpa | 23.01874914 | 55.39111556 | 39.20493235 | 1.267760317 |
| homeostatic | 9dpa | 13.30445132 | 32.01579274 | 22.66012203 | 1.264105582 |
| homeostatic | 9dpa | 51.69553579 | 44.57652423 | 48.13603001 | -0.209121073 |
| homeostatic | 9dpa | 505.8254087 | 542.4947423 | 524.1600755 | 0.102864099 |
| homeostatic | 9dpa | 43.80918111 | 75.29619432 | 59.55268771 | 0.782402042 |
| homeostatic | 9dpa | 54.38919535 | 26.78538893 | 40.58729214 | -1.024489177 |
| homeostatic | 9dpa | 97.99402614 | 68.04124714 | 83.01763664 | -0.525376842 |
| homeostatic | 9dpa | 78.78193373 | 44.47465832 | 61.62829602 | -0.826869278 |
| homeostatic | 9dpa | 99.15504472 | 93.75391764 | 96.45448118 | -0.09140055 |
| homeostatic | 9dpa | 91.04834308 | 95.84462652 | 93.4464848 | 0.081033938 |
| homeostatic | 9dpa | 114.9875626 | 129.2255001 | 122.1065314 | 0.161866037 |
| homeostatic | 9dpa | 49.59582408 | 61.40098553 | 55.4984048 | 0.307609303 |
| homeostatic | 9dpa | 57.59096637 | 52.02108549 | 54.80602593 | -0.146022503 |
| homeostatic | 9dpa | 71.88292848 | 60.49822704 | 66.19057776 | -0.255787558 |
| homeostatic | 9dpa | 31.99699097 | 37.10704399 | 34.55201748 | 0.20379691 |
| homeostatic | 9dpa | 79.8273024 | 88.28472164 | 84.05601202 | 0.147258387 |
| homeostatic | 9dpa | 75.69099303 | 57.64179837 | 66.6663957 | -0.389384972 |
| homeostatic | 9dpa | 72.8482739 | 86.56857758 | 79.70842574 | 0.24940049 |
| homeostatic | 9dpa | 19.07559917 | 27.85952413 | 23.46756165 | 0.547966936 |
| homeostatic | 9dpa | 41.05392576 | 28.33204775 | 34.69298675 | -0.538811192 |
| homeostatic | 9dpa | 95.71497757 | 47.95857218 | 71.83677487 | -0.99561913 |
| homeostatic | 9dpa | 76.40866507 | 58.5888496 | 67.49875733 | -0.381812471 |
| homeostatic | 9dpa | 48.3485076 | 20.02179883 | 34.18515322 | -1.271760896 |
| homeostatic | 9dpa | 48.3485076 | 20.02179883 | 34.18515322 | -1.271760896 |
| homeostatic | 9dpa | 56.50757116 | 52.62309582 | 54.56533349 | -0.096128651 |
| homeostatic | 9dpa | 2384.687854 | 2316.443101 | 2350.565478 | -0.042146739 |
| homeostatic | 9dpa | 49.18451525 | 43.6355145 | 46.41001488 | -0.175504907 |
| homeostatic | 9dpa | 21.89143382 | 17.2650792 | 19.57825651 | -0.341932914 |
| homeostatic | 9dpa | 424.4232645 | 443.378798 | 433.9010312 | 0.062738421 |
| homeostatic | 9dpa | 39.89888704 | 46.47537455 | 43.1871308 | 0.217217111 |
| homeostatic | 9dpa | 47.80526684 | 24.2979881 | 36.05162747 | -0.974457564 |
| homeostatic | 9dpa | 31.1338053 | 24.21504944 | 27.67442737 | -0.364924455 |
| homeostatic | 9dpa | 37.82551858 | 44.56394633 | 41.19473246 | 0.244410681 |

| | | | | | |
|---|---|---|---|---|---|
| homeostatic | 9dpa | 166.8088397 | 190.8369749 | 178.8229073 | 0.196473259 |
| homeostatic | 9dpa | 41.25031002 | 59.92133667 | 50.58582334 | 0.541146802 |
| homeostatic | 9dpa | 145.0031933 | 99.09198695 | 122.0475901 | -0.550583053 |
| homeostatic | 9dpa | 36.42633036 | 32.02212314 | 34.22422675 | -0.181032803 |
| homeostatic | 9dpa | 1083.372159 | 1148.197632 | 1115.784895 | 0.084240527 |
| homeostatic | 9dpa | 598.1715678 | 647.5804121 | 622.87599 | 0.113560938 |
| homeostatic | 9dpa | 95.35015509 | 137.7177939 | 116.5339745 | 0.530253211 |
| homeostatic | 9dpa | 92.09005544 | 167.048052 | 129.5690537 | 0.859411978 |
| homeostatic | 9dpa | 324.2447333 | 358.7827672 | 341.5137503 | 0.147879058 |
| homeostatic | 9dpa | 198.7409074 | 210.8352954 | 204.7881014 | 0.091150845 |
| homeostatic | 9dpa | 83.51619771 | 102.2505219 | 92.88335978 | 0.288766444 |
| homeostatic | 9dpa | 44.99450051 | 18.51561831 | 31.75505941 | -1.280187049 |
| homeostatic | 9dpa | 67.24731107 | 157.8138176 | 112.5305643 | 1.230645068 |
| homeostatic | 9dpa | 260.066895 | 327.8637932 | 293.9653441 | 0.334667773 |
| homeostatic | 9dpa | 93.8599146 | 76.94486786 | 85.40239123 | -0.285468181 |
| homeostatic | 9dpa | 40.10130662 | 31.46373692 | 35.78252177 | -0.344356895 |
| homeostatic | 9dpa | 20.01028169 | 39.38681459 | 29.69854814 | 0.977977548 |
| homeostatic | 9dpa | 367.775374 | 343.1513039 | 355.4633389 | -0.101393761 |
| homeostatic | 9dpa | 11.17274359 | 32.52500951 | 21.84887655 | 1.541287687 |
| homeostatic | 9dpa | 829.7369856 | 893.6839269 | 861.7104563 | 0.105573404 |
| homeostatic | 9dpa | 87.07767306 | 82.10481783 | 84.59124545 | -0.092898798 |
| homeostatic | 9dpa | 70.91194614 | 42.02837605 | 56.4701611 | -0.754956304 |
| homeostatic | 9dpa | 906.1433938 | 824.1876907 | 865.1655422 | -0.136696031 |
| homeostatic | 9dpa | 42.29513364 | 35.59447818 | 38.94480591 | -0.258791381 |
| homeostatic | 9dpa | 234.4367805 | 207.1367011 | 220.7867408 | -0.181659112 |
| homeostatic | 9dpa | 71.11322111 | 47.3099021 | 59.2115616 | -0.588687992 |
| homeostatic | 9dpa | 287.5940265 | 313.0214281 | 300.3077273 | 0.120375241 |
| homeostatic | 9dpa | 51.55818801 | 26.22648371 | 38.89233586 | -0.975766888 |
| homeostatic | 9dpa | 121.6297924 | 114.9394955 | 118.2846439 | -0.080907523 |
| homeostatic | 9dpa | 43.7282878 | 56.03737557 | 49.88283169 | 0.359619699 |
| homeostatic | 9dpa | 28.01626541 | 22.56277469 | 25.28952005 | -0.325373222 |
| homeostatic | 9dpa | 193.7280847 | 210.341546 | 202.0348154 | 0.123423983 |
| homeostatic | 9dpa | 446.4052358 | 413.1982584 | 429.8017471 | -0.113940607 |
| homeostatic | 9dpa | 78.04203857 | 71.78623374 | 74.91413616 | -0.113355801 |
| homeostatic | 9dpa | 33.19658926 | 26.48035638 | 29.83847282 | -0.324409876 |
| homeostatic | 9dpa | 90.97505816 | 95.97665714 | 93.47585765 | 0.070608369 |
| homeostatic | 9dpa | 117.0650433 | 104.2085744 | 110.6368089 | -0.167656353 |
| homeostatic | 9dpa | 23.23855051 | 29.95098596 | 26.59476824 | 0.374939287 |
| homeostatic | 9dpa | 86.69255649 | 81.81445616 | 84.25350632 | -0.085283478 |
| homeostatic | 9dpa | 390.5329134 | 426.6887603 | 408.6108369 | 0.127519656 |
| homeostatic | 9dpa | 633.8200898 | 661.2097646 | 647.5149272 | 0.062937917 |
| homeostatic | 9dpa | 119.2611554 | 109.144256 | 114.2027057 | -0.128692216 |
| homeostatic | 9dpa | 124.8499437 | 137.1019006 | 130.9759221 | 0.139646606 |
| homeostatic | 9dpa | 60.07971398 | 65.52692817 | 62.80332107 | 0.115346961 |
| homeostatic | 9dpa | 132.2047715 | 150.149457 | 141.1771143 | 0.187457267 |

| | | | | | |
|---|---|---|---|---|---|
| homeostatic | 9dpa | 50.53112771 | 85.45752451 | 67.99432611 | 0.759318608 |
| homeostatic | 9dpa | 43.71095191 | 36.7864889 | 40.24872041 | -0.255722043 |
| homeostatic | 9dpa | 43.58360904 | 21.87410834 | 32.72885869 | -0.994769668 |
| homeostatic | 9dpa | 32.2203018 | 11.1033481 | 21.66182495 | -1.53703193 |
| homeostatic | 9dpa | 52.33415877 | 61.79974027 | 57.06694952 | 0.23614269 |
| homeostatic | 9dpa | 45.85981079 | 64.92133309 | 55.39057194 | 0.49977064 |
| homeostatic | 9dpa | 79.24413099 | 112.8566677 | 96.05039932 | 0.5098671 |
| homeostatic | 9dpa | 50.13296775 | 46.35810347 | 48.24553561 | -0.099136946 |
| homeostatic | 9dpa | 711.6664986 | 760.7242838 | 736.1953912 | 0.095151386 |
| homeostatic | 9dpa | 53.97080134 | 26.71200986 | 40.3414056 | -1.015358722 |
| homeostatic | 9dpa | 59.69852267 | 54.24842098 | 56.97347183 | -0.142903722 |
| homeostatic | 9dpa | 22.08955629 | 37.29263128 | 29.69109379 | 0.754320965 |
| homeostatic | 9dpa | 318.3563337 | 308.2265575 | 313.2914456 | -0.051866577 |
| homeostatic | 9dpa | 5835.452719 | 5538.939175 | 5687.195947 | -0.07505211 |
| homeostatic | 9dpa | 36.78120139 | 44.93682998 | 40.85901569 | 0.291003024 |
| homeostatic | 9dpa | 45.21135698 | 26.61437743 | 35.91286721 | -0.767502336 |
| homeostatic | 9dpa | 264.013282 | 221.5193896 | 242.7663358 | -0.252851557 |
| homeostatic | 9dpa | 97.99757121 | 89.15764998 | 93.5776106 | -0.148171012 |
| homeostatic | 9dpa | 761.1765825 | 784.0710278 | 772.6238052 | 0.040846161 |
| homeostatic | 9dpa | 7111.167034 | 7503.912372 | 7307.539703 | 0.077733561 |
| homeostatic | 9dpa | 70.96642795 | 41.84493134 | 56.40567964 | -0.762423925 |
| homeostatic | 9dpa | 1400.710654 | 1498.947173 | 1449.828913 | 0.098313797 |
| homeostatic | 9dpa | 56.64704222 | 43.26918602 | 49.95811412 | -0.394290074 |
| homeostatic | 9dpa | 85.08477669 | 70.13895025 | 77.61186347 | -0.283342554 |
| homeostatic | 9dpa | 42.13479469 | 14.52609346 | 28.33044407 | -1.533811764 |
| homeostatic | 9dpa | 27.03513651 | 22.02319716 | 24.52916684 | -0.28862972 |
| homeostatic | 9dpa | 407.9350771 | 430.0964829 | 419.01578 | 0.073556007 |
| homeostatic | 9dpa | 7975.06638 | 8294.17727 | 8134.621825 | 0.056741046 |
| homeostatic | 9dpa | 424.300465 | 377.4209511 | 400.860708 | -0.165991084 |
| homeostatic | 9dpa | 98.41390657 | 92.11347109 | 95.26368883 | -0.105739721 |
| homeostatic | 9dpa | 37.06974468 | 12.83512474 | 24.95243471 | -1.533264224 |
| homeostatic | 9dpa | 50.94769154 | 47.48746451 | 49.21757803 | -0.09998365 |
| homeostatic | 9dpa | 21.15324371 | 28.85306088 | 25.00315229 | 0.439092748 |
| homeostatic | 9dpa | 39.35657172 | 45.60343004 | 42.48000088 | 0.200969364 |
| homeostatic | 9dpa | 44.68161694 | 26.63463434 | 35.65812564 | -0.745425378 |
| homeostatic | 9dpa | 31.07436565 | 28.0395405 | 29.55695308 | -0.149349056 |
| homeostatic | 9dpa | 112.9917099 | 106.5417566 | 109.7667332 | -0.095196083 |
| homeostatic | 9dpa | 169.9018259 | 145.8491183 | 157.8754721 | -0.217801886 |
| homeostatic | 9dpa | 548.7384377 | 574.8101897 | 561.7743137 | 0.068059958 |
| homeostatic | 9dpa | 40.16405561 | 50.38570058 | 45.27487809 | 0.32514847 |
| homeostatic | 9dpa | 89.37130776 | 84.35282598 | 86.86206687 | -0.078692537 |
| homeostatic | 9dpa | 72.82925174 | 65.97854264 | 69.40389719 | -0.142925501 |
| homeostatic | 9dpa | 9.873587355 | 28.56162613 | 19.21760674 | 1.53233473 |
| homeostatic | 9dpa | 354.0302602 | 364.8227958 | 359.426528 | 0.040339942 |
| homeostatic | 9dpa | 7.794937386 | 19.4240221 | 13.60947974 | 1.315587793 |

| | | | | | |
|---|---|---|---|---|---|
| homeostatic | 9dpa | 68.68632557 | 40.83425819 | 54.76029188 | -0.751709839 |
| homeostatic | 9dpa | 31.70036001 | 37.97495589 | 34.83765795 | 0.250724922 |
| homeostatic | 9dpa | 49.656717 | 25.03555371 | 37.34613535 | -0.98808662 |
| homeostatic | 9dpa | 17.62873019 | 6.09141641 | 11.8600733 | -1.534888187 |
| homeostatic | 9dpa | 65.44124772 | 57.75857986 | 61.59991379 | -0.175979656 |
| homeostatic | 9dpa | 151.9859234 | 145.2036423 | 148.5947828 | -0.070335483 |
| homeostatic | 9dpa | 112.008054 | 97.48462909 | 104.7463416 | -0.20443554 |
| homeostatic | 9dpa | 61.92609609 | 71.21447085 | 66.57028347 | 0.202551472 |
| homeostatic | 9dpa | 128.56733 | 89.2422005 | 108.9047653 | -0.525474869 |
| homeostatic | 9dpa | 29.61085478 | 71.72909058 | 50.66997268 | 1.276375058 |
| homeostatic | 9dpa | 25.77953096 | 20.76945752 | 23.27449424 | -0.324184651 |
| homeostatic | 9dpa | 2487.661494 | 2219.820044 | 2353.740769 | -0.164260972 |
| homeostatic | 9dpa | 58.60611938 | 29.72005329 | 44.16308634 | -0.976112061 |
| homeostatic | 9dpa | 81.53511571 | 56.69442541 | 69.11477056 | -0.523446452 |
| homeostatic | 9dpa | 74.38684223 | 78.26128325 | 76.32406274 | 0.073008986 |
| homeostatic | 9dpa | 240.478328 | 229.2874465 | 234.8828873 | -0.065193904 |
| homeostatic | 9dpa | 34.3953568 | 20.62383705 | 27.50959692 | -0.738185118 |
| homeostatic | 9dpa | 7.794937386 | 22.53261693 | 15.16377716 | 1.531289243 |
| homeostatic | 9dpa | 67.79087543 | 74.81418174 | 71.30252858 | 0.144640641 |
| homeostatic | 9dpa | 2560.765745 | 2481.28271 | 2521.024227 | -0.046357314 |
| homeostatic | 9dpa | 160.2553885 | 151.4121262 | 155.8337573 | -0.081165134 |
| homeostatic | 9dpa | 77.82867078 | 73.62648029 | 75.72757553 | -0.087438218 |
| homeostatic | 9dpa | 1306.935987 | 1415.697161 | 1361.316574 | 0.115766331 |
| homeostatic | 9dpa | 38.90818849 | 66.53484771 | 52.7215181 | 0.775239694 |
| homeostatic | 9dpa | 61.01945105 | 42.48371743 | 51.75158424 | -0.524362487 |
| homeostatic | 9dpa | 8.902838564 | 25.68242251 | 17.29263054 | 1.528992346 |
| homeostatic | 9dpa | 60.84635021 | 41.36341033 | 51.10488027 | -0.555190814 |
| homeostatic | 9dpa | 55.27873233 | 48.83436186 | 52.0565471 | -0.168103853 |
| homeostatic | 9dpa | 10.1334186 | 29.23626111 | 19.68483985 | 1.527858348 |
| homeostatic | 9dpa | 221.6427612 | 234.8769701 | 228.2598656 | 0.084575334 |
| homeostatic | 9dpa | 48.8725453 | 41.30438799 | 45.08846665 | -0.239270992 |
| homeostatic | 9dpa | 31.47962192 | 39.56039659 | 35.52000926 | 0.329894851 |
| homeostatic | 9dpa | 410.0034901 | 381.069837 | 395.5366636 | -0.107246219 |
| homeostatic | 9dpa | 38.08761218 | 46.36816047 | 42.22788633 | 0.28643098 |
| homeostatic | 9dpa | 2821.290212 | 2411.588259 | 2616.439235 | -0.226588595 |
| homeostatic | 9dpa | 60.90297176 | 88.60930029 | 74.75613602 | 0.54087205 |
| homeostatic | 9dpa | 78.85255699 | 74.92110934 | 76.88683316 | -0.083291278 |
| homeostatic | 9dpa | 211.2685098 | 196.1558714 | 203.7121906 | -0.104938828 |
| homeostatic | 9dpa | 74.78141639 | 94.41060622 | 84.59601131 | 0.337387581 |
| homeostatic | 9dpa | 38.78689871 | 29.78008354 | 34.28349112 | -0.385563093 |
| homeostatic | 9dpa | 469.0636634 | 533.9140391 | 501.4888513 | 0.186467303 |
| homeostatic | 9dpa | 24.7680377 | 12.4097688 | 18.58890325 | -0.996787601 |
| homeostatic | 9dpa | 40.1845606 | 31.98503254 | 36.08479657 | -0.33293051 |
| homeostatic | 9dpa | 779.976847 | 759.1441699 | 769.5605085 | -0.03439068 |
| homeostatic | 9dpa | 35.65311549 | 31.26576766 | 33.45944158 | -0.188011963 |

| | | | | | |
| --- | --- | --- | --- | --- | --- |
| homeostatic | 9dpa | 158.9477497 | 150.4763062 | 154.7120279 | -0.084350158 |
| homeostatic | 9dpa | 47732.3634 | 49250.80683 | 48491.58511 | 0.045237234 |
| homeostatic | 9dpa | 53.67869049 | 48.11284504 | 50.89576776 | -0.163575671 |
| homeostatic | 9dpa | 27.24332364 | 39.00478881 | 33.12405622 | 0.521033266 |
| homeostatic | 9dpa | 42.28786094 | 50.92362252 | 46.60574173 | 0.263825383 |
| homeostatic | 9dpa | 13.56644901 | 22.54974768 | 18.05809835 | 0.731788483 |
| homeostatic | 9dpa | 207.3782985 | 185.5324823 | 196.4553904 | -0.15828224 |
| homeostatic | 9dpa | 448.8855943 | 468.2397149 | 458.5626546 | 0.063219695 |
| homeostatic | 9dpa | 8.346411154 | 24.03385843 | 16.19013479 | 1.525933391 |
| homeostatic | 9dpa | 1540.447903 | 1170.485454 | 1355.466678 | -0.396481815 |
| homeostatic | 9dpa | 739.8005149 | 801.8604604 | 770.8304877 | 0.115651673 |
| homeostatic | 9dpa | 209.5405349 | 178.0951229 | 193.8178289 | -0.236826597 |
| homeostatic | 9dpa | 92.96401768 | 60.67434925 | 76.81918347 | -0.616626266 |
| homeostatic | 9dpa | 16.36272529 | 46.97812017 | 31.67042273 | 1.522701322 |
| homeostatic | 9dpa | 77.67516521 | 130.9750225 | 104.3250938 | 0.754068262 |
| homeostatic | 9dpa | 883.4497129 | 915.5473607 | 899.4985368 | 0.053538534 |
| homeostatic | 9dpa | 31.99819733 | 39.22781556 | 35.61300645 | 0.298594756 |
| homeostatic | 9dpa | 173.6810123 | 101.6134699 | 137.6472411 | -0.773859984 |
| homeostatic | 9dpa | 10.29390709 | 29.57273667 | 19.93332188 | 1.524060301 |
| homeostatic | 9dpa | 281.6358492 | 293.2591883 | 287.4475188 | 0.057593944 |
| homeostatic | 9dpa | 61.78622664 | 43.38064541 | 52.58343602 | -0.507461225 |
| homeostatic | 9dpa | 39.28821354 | 32.35744172 | 35.82282763 | -0.28684582 |
| homeostatic | 9dpa | 30.972195 | 61.61620593 | 46.29420046 | 0.991602852 |
| homeostatic | 9dpa | 108.8082242 | 74.42641712 | 91.61732065 | -0.547396406 |
| homeostatic | 9dpa | 415.0968871 | 455.0762603 | 435.0865737 | 0.13112206 |
| homeostatic | 9dpa | 50.75422052 | 43.37862686 | 47.06642369 | -0.230014426 |
| homeostatic | 9dpa | 387.8651008 | 406.6229414 | 397.2440211 | 0.06309303 |
| homeostatic | 9dpa | 65.8868079 | 32.67231474 | 49.27956132 | -1.012206466 |
| homeostatic | 9dpa | 20.76184738 | 13.7782891 | 17.27006824 | -0.592113946 |
| homeostatic | 9dpa | 27.48979508 | 40.65830255 | 34.07404882 | 0.567438391 |
| homeostatic | 9dpa | 312.5824326 | 294.9199229 | 303.7511778 | -0.08294421 |
| homeostatic | 9dpa | 162.4303477 | 168.820317 | 165.6253323 | 0.061642179 |
| homeostatic | 9dpa | 78.25568866 | 70.72431005 | 74.48999936 | -0.137525613 |
| homeostatic | 9dpa | 33.89002039 | 17.25901316 | 25.57451677 | -0.975514229 |
| homeostatic | 9dpa | 31.29679002 | 10.91378773 | 21.10528888 | -1.520757313 |
| homeostatic | 9dpa | 28.11789049 | 24.68707881 | 26.40248465 | -0.182228462 |
| homeostatic | 9dpa | 39.28974238 | 13.70200404 | 26.49587321 | -1.519561197 |
| homeostatic | 9dpa | 137.4138159 | 103.1207289 | 120.2672724 | -0.413454759 |
| homeostatic | 9dpa | 11.70831172 | 22.75323368 | 17.2307727 | 0.960057535 |
| homeostatic | 9dpa | 49.27654553 | 42.56302258 | 45.91978405 | -0.218213628 |
| homeostatic | 9dpa | 48.49871003 | 20.62472308 | 34.56171656 | -1.233067593 |
| homeostatic | 9dpa | 107.3941779 | 127.5092122 | 117.451695 | 0.249057881 |
| homeostatic | 9dpa | 175.5866559 | 162.7114332 | 169.1490446 | -0.107679989 |
| homeostatic | 9dpa | 97.41283659 | 55.97499579 | 76.69391619 | -0.800060041 |
| homeostatic | 9dpa | 9572.254443 | 9994.953545 | 9783.603994 | 0.062423912 |

| | | | | | |
|---|---|---|---|---|---|
| homeostatic | 9dpa | 40.07153122 | 20.50189949 | 30.28671536 | -0.965223128 |
| homeostatic | 9dpa | 73.4272281 | 63.89296447 | 68.66009628 | -0.20043188 |
| homeostatic | 9dpa | 382.747495 | 429.1514981 | 405.9494966 | 0.166555207 |
| homeostatic | 9dpa | 382.747495 | 429.1514981 | 405.9494966 | 0.166555207 |
| homeostatic | 9dpa | 62.00103716 | 58.17839542 | 60.08971629 | -0.094018363 |
| homeostatic | 9dpa | 29.89779598 | 33.85540132 | 31.87659865 | 0.178511338 |
| homeostatic | 9dpa | 180.1728597 | 202.2571715 | 191.2150156 | 0.166752368 |
| homeostatic | 9dpa | 30.65934126 | 23.82555969 | 27.24245047 | -0.366206627 |
| homeostatic | 9dpa | 41.92428869 | 33.59861583 | 37.76145226 | -0.329601906 |
| homeostatic | 9dpa | 186.0283222 | 198.9291188 | 192.4787205 | 0.099003277 |
| homeostatic | 9dpa | 169.1194326 | 137.9660171 | 153.5427249 | -0.293524354 |
| homeostatic | 9dpa | 11.68497562 | 27.58386711 | 19.63442136 | 1.24089324 |
| homeostatic | 9dpa | 221.4105398 | 233.3178225 | 227.3641811 | 0.070928891 |
| homeostatic | 9dpa | 542.651599 | 525.0363872 | 533.8439931 | -0.042650751 |
| homeostatic | 9dpa | 109.3388455 | 73.37864059 | 91.35874304 | -0.576096138 |
| homeostatic | 9dpa | 946.5772846 | 964.5715966 | 955.5744406 | 0.030535187 |
| homeostatic | 9dpa | 34.02303232 | 11.91833011 | 22.97068122 | -1.516251941 |
| homeostatic | 9dpa | 9.873587355 | 28.26666036 | 19.07012386 | 1.51723787 |
| homeostatic | 9dpa | 112.1544414 | 56.3196306 | 84.237036 | -0.993213801 |
| homeostatic | 9dpa | 108.5912812 | 101.9893003 | 105.2902907 | -0.092760282 |
| homeostatic | 9dpa | 64.11247757 | 56.41726856 | 60.26487307 | -0.183508347 |
| homeostatic | 9dpa | 62.19984332 | 49.65866847 | 55.9292559 | -0.328998912 |
| homeostatic | 9dpa | 795.3739119 | 819.9958065 | 807.6848592 | 0.047822812 |
| homeostatic | 9dpa | 43043.31795 | 40020.49059 | 41531.90427 | -0.10500972 |
| homeostatic | 9dpa | 131.8922993 | 120.8267021 | 126.3595007 | -0.125526214 |
| homeostatic | 9dpa | 398.4938397 | 363.0994266 | 380.7966331 | -0.133463196 |
| homeostatic | 9dpa | 26.2764791 | 23.12389168 | 24.70018539 | -0.195399953 |
| homeostatic | 9dpa | 7.559294309 | 18.39369306 | 12.97649368 | 1.28194532 |
| homeostatic | 9dpa | 19.67827991 | 29.85312476 | 24.76570234 | 0.604940057 |
| homeostatic | 9dpa | 43.99306786 | 49.58903499 | 46.79105143 | 0.180416027 |
| homeostatic | 9dpa | 105.7791531 | 111.1888268 | 108.48399 | 0.074677404 |
| homeostatic | 9dpa | 676.2488703 | 629.4775055 | 652.8631879 | -0.103896535 |
| homeostatic | 9dpa | 1863.044844 | 1972.350303 | 1917.697573 | 0.08265737 |
| homeostatic | 9dpa | 41.25166344 | 33.81068147 | 37.53117245 | -0.279417016 |
| homeostatic | 9dpa | 446.5175797 | 477.5109068 | 462.0142432 | 0.094903784 |
| homeostatic | 9dpa | 31538.92253 | 35211.41688 | 33375.1697 | 0.158885833 |
| homeostatic | 9dpa | 27.97943597 | 19.17553106 | 23.57748352 | -0.542343043 |
| homeostatic | 9dpa | 71.00587328 | 79.08259849 | 75.04423589 | 0.1628601 |
| homeostatic | 9dpa | 272.3877845 | 280.4370218 | 276.4124032 | 0.046869687 |
| homeostatic | 9dpa | 33.31825535 | 11.67521479 | 22.49673507 | -1.513764576 |
| homeostatic | 9dpa | 89.30071598 | 205.1179753 | 147.2093457 | 1.199857576 |
| homeostatic | 9dpa | 302.7623888 | 339.178239 | 320.9703139 | 0.166430685 |
| homeostatic | 9dpa | 45.8021758 | 63.65664411 | 54.72940996 | 0.473842935 |
| homeostatic | 9dpa | 33.82913978 | 37.65228011 | 35.74070994 | 0.173686645 |
| homeostatic | 9dpa | 11.96318932 | 28.6305779 | 20.29688361 | 1.259714985 |

| | | | | | |
|---|---|---|---|---|---|
| homeostatic | 9dpa | 330.2301548 | 341.7669422 | 335.9985485 | 0.051902787 |
| homeostatic | 9dpa | 41.43357786 | 24.64834381 | 33.04096083 | -0.75282103 |
| homeostatic | 9dpa | 157.7468334 | 149.7835135 | 153.7651734 | -0.081762526 |
| homeostatic | 9dpa | 150.6381128 | 52.93334407 | 101.7857285 | -1.508903258 |
| homeostatic | 9dpa | 34.82097116 | 20.67779317 | 27.74938216 | -0.755624075 |
| homeostatic | 9dpa | 195.6921297 | 221.5810561 | 208.6365929 | 0.18020899 |
| homeostatic | 9dpa | 45.78843121 | 51.27432772 | 48.53137947 | 0.168199485 |
| homeostatic | 9dpa | 312.6254329 | 283.0881223 | 297.8567776 | -0.142803677 |
| homeostatic | 9dpa | 178.6606226 | 121.4421229 | 150.0513727 | -0.558554984 |
| homeostatic | 9dpa | 36.15447324 | 29.50034894 | 32.82741109 | -0.287352189 |
| homeostatic | 9dpa | 19.47495936 | 55.44893511 | 37.46194723 | 1.509691593 |
| homeostatic | 9dpa | 34.76704786 | 29.49302525 | 32.13003655 | -0.24719409 |
| homeostatic | 9dpa | 89.1793593 | 102.356368 | 95.76786365 | 0.200451923 |
| homeostatic | 9dpa | 128.7173095 | 105.3820332 | 117.0496714 | -0.290113786 |
| homeostatic | 9dpa | 16.23326083 | 31.83323428 | 24.03324756 | 0.974216154 |
| homeostatic | 9dpa | 33.84006898 | 14.17694399 | 24.00850649 | -1.255969877 |
| homeostatic | 9dpa | 141.1172653 | 83.06814025 | 112.0927028 | -0.765606261 |
| homeostatic | 9dpa | 66.84864164 | 98.03285018 | 82.44074591 | 0.551596024 |
| homeostatic | 9dpa | 90.412214 | 85.35450968 | 87.88336184 | -0.091787139 |
| homeostatic | 9dpa | 36.49992519 | 42.6494955 | 39.57471035 | 0.226031209 |
| homeostatic | 9dpa | 59.03107833 | 20.78067815 | 39.90587824 | -1.507933423 |
| homeostatic | 9dpa | 347.3684672 | 324.634625 | 336.0015461 | -0.100345526 |
| homeostatic | 9dpa | 57.8180166 | 63.31224112 | 60.56512886 | 0.131170299 |
| homeostatic | 9dpa | 10183.54936 | 10718.86547 | 10451.20741 | 0.074065728 |
| homeostatic | 9dpa | 29.69252685 | 12.52079679 | 21.10666182 | -1.245630132 |
| homeostatic | 9dpa | 353.2917497 | 551.952792 | 452.6222708 | 0.643675276 |
| homeostatic | 9dpa | 262.8764499 | 309.9233328 | 286.3998913 | 0.2383067 |
| homeostatic | 9dpa | 207.1956083 | 142.9821778 | 175.088893 | -0.53560218 |
| homeostatic | 9dpa | 21.16141922 | 27.36217967 | 24.26179944 | 0.368362597 |
| homeostatic | 9dpa | 117.1489805 | 140.7708185 | 128.9598995 | 0.26395045 |
| homeostatic | 9dpa | 157.3222166 | 208.8775893 | 183.099903 | 0.40944115 |
| homeostatic | 9dpa | 92.32488982 | 82.68329686 | 87.50409334 | -0.1567862 |
| homeostatic | 9dpa | 56.52720637 | 63.7073308 | 60.11726858 | 0.173342732 |
| homeostatic | 9dpa | 31.36772883 | 26.36924214 | 28.86848549 | -0.26816915 |
| homeostatic | 9dpa | 435.8371634 | 402.6840686 | 419.260616 | -0.112873248 |
| homeostatic | 9dpa | 29.9679506 | 72.60311045 | 51.28553052 | 1.275380213 |
| homeostatic | 9dpa | 50.06999175 | 99.06350412 | 74.56674794 | 0.984751053 |
| homeostatic | 9dpa | 192.5879055 | 282.7558192 | 237.6718624 | 0.554092426 |
| homeostatic | 9dpa | 81.9893646 | 93.39131368 | 87.69033914 | 0.193471979 |
| homeostatic | 9dpa | 18712.29789 | 17718.62564 | 18215.46177 | -0.078672982 |
| homeostatic | 9dpa | 44.79180877 | 74.14549093 | 59.46864985 | 0.727420937 |
| homeostatic | 9dpa | 43.06998516 | 36.17695712 | 39.62347114 | -0.265675653 |
| homeostatic | 9dpa | 76.50695715 | 72.22635346 | 74.3666553 | -0.092466329 |
| homeostatic | 9dpa | 53.09482573 | 36.8273786 | 44.96110217 | -0.528304947 |
| homeostatic | 9dpa | 42.53348378 | 25.77459157 | 34.15403768 | -0.721353349 |

| | | | | | |
|---|---|---|---|---|---|
| homeostatic | 9dpa | 35.73357019 | 23.00580199 | 29.36968609 | -0.630226502 |
| homeostatic | 9dpa | 18.41290535 | 36.96989638 | 27.69140087 | 1.002275516 |
| homeostatic | 9dpa | 88.37266153 | 97.84811389 | 93.11038771 | 0.141375625 |
| homeostatic | 9dpa | 48.18476292 | 56.38483648 | 52.2847997 | 0.223813225 |
| homeostatic | 9dpa | 163.8826721 | 154.1414396 | 159.0120559 | -0.09063756 |
| homeostatic | 9dpa | 677.1214758 | 656.2230354 | 666.6722556 | -0.042658756 |
| homeostatic | 9dpa | 23.35787647 | 9.684062309 | 16.52096939 | -1.264165086 |
| homeostatic | 9dpa | 55.39299261 | 36.11130395 | 45.75214828 | -0.61835971 |
| homeostatic | 9dpa | 85.18333004 | 146.0202656 | 115.6017978 | 0.778219217 |
| homeostatic | 9dpa | 36.38495626 | 70.2308057 | 53.30788098 | 0.948508795 |
| homeostatic | 9dpa | 349.6406158 | 430.1464585 | 389.8935372 | 0.299786021 |
| homeostatic | 9dpa | 64.23062244 | 126.8476545 | 95.53913848 | 0.981512371 |
| homeostatic | 9dpa | 32.79111005 | 11.52069482 | 22.15590243 | -1.505757256 |
| homeostatic | 9dpa | 138.1387331 | 69.77584007 | 103.9572866 | -0.985092192 |
| homeostatic | 9dpa | 28.8553126 | 10.1583823 | 19.50684745 | -1.506173467 |
| homeostatic | 9dpa | 72.88404765 | 42.35544088 | 57.61974426 | -0.78163845 |
| homeostatic | 9dpa | 321.7692626 | 351.2167382 | 336.4930004 | 0.125826823 |
| homeostatic | 9dpa | 32.7554245 | 29.76498774 | 31.26020612 | -0.137538891 |
| homeostatic | 9dpa | 774.8462163 | 682.4397707 | 728.6429935 | -0.182592028 |
| homeostatic | 9dpa | 1196.515142 | 1097.89494 | 1147.205041 | -0.123893064 |
| homeostatic | 9dpa | 54.81745461 | 42.85974577 | 48.83860019 | -0.359863328 |
| homeostatic | 9dpa | 54.81745461 | 42.85974577 | 48.83860019 | -0.359863328 |
| homeostatic | 9dpa | 54.81745461 | 42.85974577 | 48.83860019 | -0.359863328 |
| homeostatic | 9dpa | 54.81745461 | 42.85974577 | 48.83860019 | -0.359863328 |
| homeostatic | 9dpa | 54.81745461 | 42.85974577 | 48.83860019 | -0.359863328 |
| homeostatic | 9dpa | 45.78767981 | 31.51004463 | 38.64886222 | -0.537537394 |
| homeostatic | 9dpa | 116.4775222 | 125.9646388 | 121.2210805 | 0.109672209 |
| homeostatic | 9dpa | 296.1845289 | 318.72691 | 307.4557194 | 0.104621186 |
| homeostatic | 9dpa | 38.10936055 | 89.65072249 | 63.88004152 | 1.233386239 |
| homeostatic | 9dpa | 251.841039 | 261.752673 | 256.796856 | 0.058199089 |
| homeostatic | 9dpa | 42.84346914 | 48.15855053 | 45.50100984 | 0.171992775 |
| homeostatic | 9dpa | 45.8642125 | 90.85618489 | 68.3601987 | 0.985093214 |
| homeostatic | 9dpa | 15.29559813 | 37.14855254 | 26.22207534 | 1.280129486 |
| homeostatic | 9dpa | 78.14635261 | 39.2309257 | 58.68863915 | -0.991979013 |
| homeostatic | 9dpa | 25.3294273 | 32.72424649 | 29.02683689 | 0.370681896 |
| homeostatic | 9dpa | 30.85534716 | 10.85282845 | 20.85408781 | -1.503588757 |
| homeostatic | 9dpa | 41.74960482 | 17.64722219 | 29.69841351 | -1.244311915 |
| homeostatic | 9dpa | 73.59494512 | 50.76808137 | 62.18151325 | -0.534552798 |
| homeostatic | 9dpa | 229.0713431 | 248.5818089 | 238.826576 | 0.117323212 |
| homeostatic | 9dpa | 121.4459821 | 127.8697443 | 124.6578632 | 0.072528974 |
| homeostatic | 9dpa | 134.1590085 | 119.3509616 | 126.7549851 | -0.16936432 |
| homeostatic | 9dpa | 109.9435214 | 98.13574674 | 104.0396341 | -0.165660065 |
| homeostatic | 9dpa | 32.18891818 | 37.73314099 | 34.96102958 | 0.219740282 |
| homeostatic | 9dpa | 45.04128578 | 76.64305233 | 60.84216905 | 0.766642765 |
| homeostatic | 9dpa | 205.4442373 | 72.73237352 | 139.0883054 | -1.498621157 |

| | | | | | |
|---|---|---|---|---|---|
| homeostatic | 9dpa | 259.2247033 | 239.4894876 | 249.3570955 | -0.109590881 |
| homeostatic | 9dpa | 48.74893153 | 17.19755893 | 32.97324523 | -1.500673327 |
| homeostatic | 9dpa | 105.2697613 | 93.93510047 | 99.60243089 | -0.163171023 |
| homeostatic | 9dpa | 470.2307161 | 496.8070809 | 483.5188985 | 0.080070552 |
| homeostatic | 9dpa | 321.7582419 | 263.0868489 | 292.4225454 | -0.289903921 |
| homeostatic | 9dpa | 2503.566081 | 2399.620497 | 2451.593289 | -0.061753113 |
| homeostatic | 9dpa | 44.13012151 | 37.53898816 | 40.83455484 | -0.231137974 |
| homeostatic | 9dpa | 28.18756246 | 56.02398196 | 42.10577221 | 0.990462741 |
| homeostatic | 9dpa | 11.72010741 | 22.74110547 | 17.23060644 | 0.954540406 |
| homeostatic | 9dpa | 337.6749118 | 305.6695431 | 321.6722275 | -0.144719067 |
| homeostatic | 9dpa | 105.6151647 | 92.6941646 | 99.15466465 | -0.197092913 |
| homeostatic | 9dpa | 63.79307797 | 38.61749488 | 51.20528642 | -0.724777536 |
| homeostatic | 9dpa | 43.97312016 | 74.89024123 | 59.43168069 | 0.76646233 |
| homeostatic | 9dpa | 193.3997033 | 169.395286 | 181.3974947 | -0.192044572 |
| homeostatic | 9dpa | 102.6043809 | 128.351479 | 115.47793 | 0.320809954 |
| homeostatic | 9dpa | 393.4313898 | 355.2568475 | 374.3441187 | -0.145747372 |
| homeostatic | 9dpa | 19.36677441 | 32.48903353 | 25.92790397 | 0.744358161 |
| homeostatic | 9dpa | 16.03883691 | 6.565443146 | 11.30214003 | -1.286593451 |
| homeostatic | 9dpa | 55.75686971 | 44.92256792 | 50.33971881 | -0.310200036 |
| homeostatic | 9dpa | 931.8755254 | 872.2046144 | 902.0400699 | -0.096064451 |
| homeostatic | 9dpa | 74.30391282 | 81.73083521 | 78.01737402 | 0.133124259 |
| homeostatic | 9dpa | 55.82424244 | 28.59228465 | 42.20826354 | -0.964629451 |
| homeostatic | 9dpa | 423.2373915 | 433.6435029 | 428.4404472 | 0.039852135 |
| homeostatic | 9dpa | 81.83655963 | 99.76972344 | 90.80314153 | 0.287123288 |
| homeostatic | 9dpa | 30.09666978 | 25.53521843 | 27.81594411 | -0.219104709 |
| homeostatic | 9dpa | 479.1458838 | 503.0656418 | 491.1057628 | 0.070551694 |
| homeostatic | 9dpa | 34145.87913 | 32200.67479 | 33173.27696 | -0.084632538 |
| homeostatic | 9dpa | 313.9182636 | 322.2782042 | 318.0982339 | 0.035867234 |
| homeostatic | 9dpa | 14.43194719 | 33.78473029 | 24.10833874 | 1.225273368 |
| homeostatic | 9dpa | 152.4849387 | 130.9736111 | 141.7292749 | -0.21818809 |
| homeostatic | 9dpa | 38.1150401 | 42.43910467 | 40.27707238 | 0.163418109 |
| homeostatic | 9dpa | 30.75357455 | 40.01887572 | 35.38622514 | 0.386007837 |
| homeostatic | 9dpa | 69.46309652 | 66.2128391 | 67.83796781 | -0.080457347 |
| homeostatic | 9dpa | 61.53786763 | 26.34861501 | 43.94324132 | -1.223480334 |
| homeostatic | 9dpa | 42.34522864 | 37.36201435 | 39.85362149 | -0.182288028 |
| homeostatic | 9dpa | 35.14650998 | 68.34897165 | 51.74774081 | 0.958956335 |
| homeostatic | 9dpa | 271.8240963 | 264.1226641 | 267.9733802 | -0.04930479 |
| homeostatic | 9dpa | 13.67480074 | 23.05233587 | 18.3635683 | 0.752396683 |
| homeostatic | 9dpa | 852.2195789 | 769.5334431 | 810.876511 | -0.146867928 |
| homeostatic | 9dpa | 223.9610339 | 208.7326534 | 216.3468436 | -0.098307695 |
| homeostatic | 9dpa | 44.37645813 | 15.73615906 | 30.05630859 | -1.496396377 |
| homeostatic | 9dpa | 291.5538868 | 266.434492 | 278.9941894 | -0.129191864 |
| homeostatic | 9dpa | 50.46398764 | 17.86542529 | 34.16470647 | -1.495597402 |
| homeostatic | 9dpa | 114.7370946 | 105.2418121 | 109.9894534 | -0.129401585 |
| homeostatic | 9dpa | 3742.883866 | 3851.167332 | 3797.025599 | 0.040623194 |

| | | | | | |
|---|---|---|---|---|---|
| homeostatic | 9dpa | 2647.017788 | 2746.127114 | 2696.572451 | 0.053106156 |
| homeostatic | 9dpa | 26.34133113 | 11.07354112 | 18.70743612 | -1.246743046 |
| homeostatic | 9dpa | 26.68037559 | 9.47354445 | 18.07696002 | -1.497348819 |
| homeostatic | 9dpa | 48.54460467 | 33.9275487 | 41.23607668 | -0.516188247 |
| homeostatic | 9dpa | 2465.953462 | 2579.814548 | 2522.884005 | 0.065770057 |
| homeostatic | 9dpa | 68.98201845 | 136.5373771 | 102.7596978 | 0.98491523 |
| homeostatic | 9dpa | 202.4448749 | 226.0892965 | 214.2670857 | 0.155848175 |
| homeostatic | 9dpa | 9.57451437 | 23.13257912 | 16.35354674 | 1.271846647 |
| homeostatic | 9dpa | 34.91199837 | 24.53741314 | 29.72470575 | -0.505934829 |
| homeostatic | 9dpa | 51.31847932 | 41.99466308 | 46.6565712 | -0.282699441 |
| homeostatic | 9dpa | 238.9056169 | 208.4645852 | 223.6851011 | -0.197640054 |
| homeostatic | 9dpa | 92.32432863 | 70.59306111 | 81.45869487 | -0.38822586 |
| homeostatic | 9dpa | 106.0294469 | 118.9591683 | 112.4943076 | 0.16329255 |
| homeostatic | 9dpa | 14.59303247 | 24.35706451 | 19.47504849 | 0.738744587 |
| homeostatic | 9dpa | 57.76141208 | 64.86675894 | 61.31408551 | 0.163937068 |
| homeostatic | 9dpa | 41.28302363 | 36.60303206 | 38.94302784 | -0.177289836 |
| homeostatic | 9dpa | 88.39489944 | 78.70093079 | 83.54791512 | -0.169102059 |
| homeostatic | 9dpa | 11.16259968 | 26.20802651 | 18.6853131 | 1.231157358 |
| homeostatic | 9dpa | 20.19448359 | 24.64355172 | 22.41901765 | 0.285776203 |
| homeostatic | 9dpa | 91.2607293 | 100.6131403 | 95.93693482 | 0.141256326 |
| homeostatic | 9dpa | 81.281789 | 73.22033466 | 77.25106183 | -0.148285488 |
| homeostatic | 9dpa | 11.17274359 | 31.46460996 | 21.31867677 | 1.494110762 |
| homeostatic | 9dpa | 51.43913469 | 35.31685157 | 43.37799313 | -0.544746249 |
| homeostatic | 9dpa | 45.31016972 | 37.66885186 | 41.48951079 | -0.267219843 |
| homeostatic | 9dpa | 37.18395674 | 72.97528478 | 55.07962076 | 0.972435715 |
| homeostatic | 9dpa | 31.92862273 | 61.72954366 | 46.82908319 | 0.951702428 |
| homeostatic | 9dpa | 98.33206618 | 41.8669545 | 70.09951034 | -1.233131972 |
| homeostatic | 9dpa | 35.90977481 | 38.48236217 | 37.19606849 | 0.105469064 |
| homeostatic | 9dpa | 2295.442155 | 2207.58171 | 2251.511933 | -0.055562369 |
| homeostatic | 9dpa | 966.0106825 | 930.2359351 | 948.1233088 | -0.05429445 |
| homeostatic | 9dpa | 17.25258449 | 22.37048102 | 19.81153275 | 0.372878401 |
| homeostatic | 9dpa | 19.66963125 | 27.48630311 | 23.57796718 | 0.479962388 |
| homeostatic | 9dpa | 65.68741902 | 72.11374885 | 68.90058393 | 0.133679976 |
| homeostatic | 9dpa | 30.01994853 | 15.71550933 | 22.86772893 | -0.930909388 |
| homeostatic | 9dpa | 100.8453957 | 126.1821059 | 113.5137508 | 0.323324737 |
| homeostatic | 9dpa | 41.43256254 | 36.00828006 | 38.7204213 | -0.193458032 |
| homeostatic | 9dpa | 51.74529663 | 22.30782552 | 37.02656107 | -1.213363806 |
| homeostatic | 9dpa | 86.45067328 | 78.77801847 | 82.61434587 | -0.125613625 |
| homeostatic | 9dpa | 75.92224781 | 68.87702952 | 72.39963867 | -0.137034352 |
| homeostatic | 9dpa | 126.4351913 | 144.355983 | 135.3955872 | 0.19234035 |
| homeostatic | 9dpa | 112.7194356 | 126.5389139 | 119.6291748 | 0.167750143 |
| homeostatic | 9dpa | 16.6494178 | 27.33103697 | 21.99022739 | 0.716502611 |
| homeostatic | 9dpa | 840.4816889 | 887.335253 | 863.9084709 | 0.079326215 |
| homeostatic | 9dpa | 84.65028387 | 101.2571146 | 92.95369922 | 0.252667892 |
| homeostatic | 9dpa | 29.82344829 | 20.36641186 | 25.09493008 | -0.548869106 |

| | | | | | |
|---|---|---|---|---|---|
| homeostatic | 9dpa | 31.72908731 | 26.43134339 | 29.08021535 | -0.263240542 |
| homeostatic | 9dpa | 79.61595552 | 94.89045198 | 87.25320375 | 0.256168145 |
| homeostatic | 9dpa | 63.02724919 | 57.30561718 | 60.16643318 | -0.142851791 |
| homeostatic | 9dpa | 63.4563789 | 92.23009361 | 77.84323625 | 0.5402101 |
| homeostatic | 9dpa | 91.64781611 | 54.24397651 | 72.94589631 | -0.758172243 |
| homeostatic | 9dpa | 29.86937464 | 25.117135 | 27.49325482 | -0.24510874 |
| homeostatic | 9dpa | 19.74643086 | 27.41222586 | 23.57932836 | 0.470141305 |
| homeostatic | 9dpa | 36.87644498 | 26.61556294 | 31.74600396 | -0.464272215 |
| homeostatic | 9dpa | 192.8239173 | 173.2115212 | 183.0177192 | -0.153309766 |
| homeostatic | 9dpa | 32.11765158 | 39.25823021 | 35.68794089 | 0.297244794 |
| homeostatic | 9dpa | 60.09359782 | 36.27016076 | 48.18187929 | -0.726390835 |
| homeostatic | 9dpa | 317.6304945 | 301.8405867 | 309.7355406 | -0.079107711 |
| homeostatic | 9dpa | 81.54559755 | 96.95126258 | 89.24843006 | 0.24901692 |
| homeostatic | 9dpa | 67.4391422 | 76.45056443 | 71.94485332 | 0.185872932 |
| homeostatic | 9dpa | 22.86334064 | 9.644742649 | 16.25404165 | -1.246492752 |
| homeostatic | 9dpa | 44.40485362 | 15.82817708 | 30.11651535 | -1.488138145 |
| homeostatic | 9dpa | 176.3557829 | 186.8859712 | 181.6208771 | 0.080929237 |
| homeostatic | 9dpa | 956.1702612 | 1008.494213 | 982.332237 | 0.077959458 |
| homeostatic | 9dpa | 1645.609713 | 1603.294741 | 1624.452227 | -0.036899571 |
| homeostatic | 9dpa | 102.4216203 | 64.25107231 | 83.33634629 | -0.671626974 |
| homeostatic | 9dpa | 100.3929748 | 90.18005241 | 95.28651358 | -0.154822749 |
| homeostatic | 9dpa | 97.95996399 | 58.18886333 | 78.07441366 | -0.750466726 |
| homeostatic | 9dpa | 102.1861573 | 96.95951956 | 99.57283845 | -0.083350056 |
| homeostatic | 9dpa | 2917.018441 | 2843.055291 | 2880.036866 | -0.036867899 |
| homeostatic | 9dpa | 2923.213642 | 2808.135427 | 2865.674534 | -0.058793798 |
| homeostatic | 9dpa | 15376.59599 | 14614.11807 | 14995.35703 | -0.073245403 |
| homeostatic | 9dpa | 58.3351815 | 25.07907498 | 41.70712824 | -1.216165656 |
| homeostatic | 9dpa | 426.552999 | 464.7367066 | 445.6448528 | 0.124352229 |
| homeostatic | 9dpa | 20.19243836 | 38.46625724 | 29.3293478 | 0.930030689 |
| homeostatic | 9dpa | 74.06438169 | 60.95768987 | 67.51103578 | -0.284687585 |
| homeostatic | 9dpa | 8.902838564 | 24.97644224 | 16.9396404 | 1.488297726 |
| homeostatic | 9dpa | 18.6293619 | 24.22556066 | 21.42746128 | 0.381076275 |
| homeostatic | 9dpa | 26.34676106 | 60.65513939 | 43.50095023 | 1.203792614 |
| homeostatic | 9dpa | 52.21648582 | 46.51967695 | 49.36808138 | -0.158960943 |
| homeostatic | 9dpa | 214.1589818 | 220.2592442 | 217.209113 | 0.048468203 |
| homeostatic | 9dpa | 265.2571901 | 232.9950349 | 249.1261125 | -0.184514801 |
| homeostatic | 9dpa | 27.61399092 | 29.92240316 | 28.76819704 | 0.132017693 |
| homeostatic | 9dpa | 42.66070071 | 83.08095446 | 62.87082759 | 0.960976898 |
| homeostatic | 9dpa | 341.7507874 | 370.6985412 | 356.2246643 | 0.116963907 |
| homeostatic | 9dpa | 93.90484449 | 89.05511426 | 91.47997937 | -0.070435304 |
| homeostatic | 9dpa | 66.00702519 | 47.67574439 | 56.84138479 | -0.465169097 |
| homeostatic | 9dpa | 43.5271278 | 25.9086109 | 34.71786935 | -0.750337206 |
| homeostatic | 9dpa | 67.31866916 | 54.24993852 | 60.78430384 | -0.305473797 |
| homeostatic | 9dpa | 102.7197516 | 147.5300486 | 125.1249001 | 0.522651528 |
| homeostatic | 9dpa | 207.4435673 | 185.9101414 | 196.6768543 | -0.160041225 |

| | | | | | |
|---|---|---|---|---|---|
| homeostatic | 9dpa | 72.28497278 | 63.75708686 | 68.02102982 | -0.179526883 |
| homeostatic | 9dpa | 40.04404614 | 36.0829285 | 38.06348732 | -0.156132168 |
| homeostatic | 9dpa | 375.1971017 | 397.6095655 | 386.4033336 | 0.083455403 |
| homeostatic | 9dpa | 7.511770038 | 21.01190739 | 14.26183872 | 1.48611919 |
| homeostatic | 9dpa | 28.58099484 | 33.03109842 | 30.80604663 | 0.200913775 |
| homeostatic | 9dpa | 48.89494687 | 81.96449812 | 65.42972249 | 0.74501365 |
| homeostatic | 9dpa | 22.46921074 | 9.490717628 | 15.97996419 | -1.240143496 |
| homeostatic | 9dpa | 48.25617289 | 134.5993777 | 91.42777531 | 1.480070826 |
| homeostatic | 9dpa | 31.91254577 | 11.42140577 | 21.66697577 | -1.483303 |
| homeostatic | 9dpa | 40.11013237 | 93.61536513 | 66.86274875 | 1.222407742 |
| homeostatic | 9dpa | 33.51129671 | 41.34100854 | 37.42615263 | 0.314642889 |
| homeostatic | 9dpa | 81.55813861 | 66.49727481 | 74.02770671 | -0.294631408 |
| homeostatic | 9dpa | 34.24423398 | 31.29331898 | 32.76877648 | -0.137341712 |
| homeostatic | 9dpa | 182.6524977 | 189.6090767 | 186.1307872 | 0.057195427 |
| homeostatic | 9dpa | 23.25848885 | 16.64870766 | 19.95359826 | -0.493242578 |
| homeostatic | 9dpa | 40.46422921 | 77.45197171 | 58.95810046 | 0.936626444 |
| homeostatic | 9dpa | 28.39062505 | 32.95251809 | 30.67157157 | 0.206566979 |
| homeostatic | 9dpa | 34.70149936 | 51.83808918 | 43.26979427 | 0.577316488 |
| homeostatic | 9dpa | 676.3173574 | 699.9905109 | 688.1539341 | 0.05329246 |
| homeostatic | 9dpa | 27.47204862 | 39.01787425 | 33.24496143 | 0.506609294 |
| homeostatic | 9dpa | 124.4951573 | 144.6388448 | 134.567001 | 0.216932402 |
| homeostatic | 9dpa | 995.3787406 | 1016.407377 | 1005.893059 | 0.030557053 |
| homeostatic | 9dpa | 122.9502618 | 44.07918016 | 83.51472099 | -1.479027291 |
| homeostatic | 9dpa | 21.04119303 | 29.23524899 | 25.13822101 | 0.473233747 |
| homeostatic | 9dpa | 1293.935288 | 1346.060536 | 1319.997912 | 0.058738039 |
| homeostatic | 9dpa | 19.87496343 | 38.28761226 | 29.08128784 | 0.943629627 |
| homeostatic | 9dpa | 100.7977506 | 69.82731387 | 85.31253224 | -0.529492156 |
| homeostatic | 9dpa | 112.7677727 | 91.32040921 | 102.0440909 | -0.303268858 |
| homeostatic | 9dpa | 50.21935886 | 46.20051378 | 48.20993632 | -0.108264611 |
| homeostatic | 9dpa | 105.6485237 | 115.0412472 | 110.3448855 | 0.12749779 |
| homeostatic | 9dpa | 30.48818492 | 24.44704439 | 27.46761466 | -0.318027007 |
| homeostatic | 9dpa | 12.83206619 | 21.64662511 | 17.23934565 | 0.754511165 |
| homeostatic | 9dpa | 109.5877798 | 131.294547 | 120.4411634 | 0.259465485 |
| homeostatic | 9dpa | 701.9450395 | 646.2832267 | 674.1141331 | -0.119864735 |
| homeostatic | 9dpa | 48.4978342 | 40.30326066 | 44.40054743 | -0.266738782 |
| homeostatic | 9dpa | 1426.02912 | 1380.202779 | 1403.11595 | -0.045428366 |
| homeostatic | 9dpa | 304.4878484 | 326.6803467 | 315.5840975 | 0.099358148 |
| homeostatic | 9dpa | 407.2488705 | 419.2090742 | 413.2289724 | 0.044051079 |
| homeostatic | 9dpa | 15.75483609 | 26.15066316 | 20.95274963 | 0.732260242 |
| homeostatic | 9dpa | 42.92981523 | 15.36092642 | 29.14537082 | -1.479973176 |
| homeostatic | 9dpa | 43.62502719 | 36.62112882 | 40.123078 | -0.25471116 |
| homeostatic | 9dpa | 44.1927298 | 22.6142674 | 33.4034986 | -0.970156614 |
| homeostatic | 9dpa | 374.5177804 | 336.6900058 | 355.6038931 | -0.152063661 |
| homeostatic | 9dpa | 15.61509928 | 29.55069132 | 22.5828953 | 0.921384804 |
| homeostatic | 9dpa | 50.29266722 | 56.222285 | 53.25747611 | 0.158960553 |

| | | | | | |
|---|---|---|---|---|---|
| homeostatic | 9dpa | 40.71135042 | 25.04014829 | 32.87574936 | -0.7012528 |
| homeostatic | 9dpa | 33.07047335 | 46.4149058 | 39.74268958 | 0.491098915 |
| homeostatic | 9dpa | 2018.499804 | 2140.234362 | 2079.367083 | 0.084542967 |
| homeostatic | 9dpa | 53.39880298 | 46.77136669 | 50.08508484 | -0.192437394 |
| homeostatic | 9dpa | 77.09317792 | 68.10097619 | 72.59707705 | -0.170237985 |
| homeostatic | 9dpa | 182.6881479 | 145.8710713 | 164.2796096 | -0.324948907 |
| homeostatic | 9dpa | 27.88688921 | 35.20182933 | 31.54435927 | 0.323898689 |
| homeostatic | 9dpa | 18.64304391 | 25.02658545 | 21.83481468 | 0.418414512 |
| homeostatic | 9dpa | 1863.910669 | 1894.539812 | 1879.22524 | 0.021917043 |
| homeostatic | 9dpa | 303.0332895 | 244.7405653 | 273.8869274 | -0.307957025 |
| homeostatic | 9dpa | 53.55868819 | 65.30501668 | 59.43185243 | 0.287431466 |
| homeostatic | 9dpa | 69.87532628 | 64.92827823 | 67.40180226 | -0.102870102 |
| homeostatic | 9dpa | 27.99671993 | 10.01799549 | 19.00735771 | -1.478282209 |
| homeostatic | 9dpa | 14.92678463 | 21.30347853 | 18.11513158 | 0.504336719 |
| homeostatic | 9dpa | 40.11898448 | 67.6792472 | 53.89911584 | 0.753769522 |
| homeostatic | 9dpa | 47.10460158 | 77.56708544 | 62.33584351 | 0.719670805 |
| homeostatic | 9dpa | 232.1161251 | 193.0213514 | 212.5687382 | -0.264426315 |
| homeostatic | 9dpa | 37.03741445 | 22.97902486 | 30.00821965 | -0.68691756 |
| homeostatic | 9dpa | 28.83912556 | 23.45496194 | 26.14704375 | -0.303710747 |
| homeostatic | 9dpa | 13.75544967 | 38.3040169 | 26.02973329 | 1.476291083 |
| homeostatic | 9dpa | 144.6512766 | 137.6741641 | 141.1627204 | -0.071162801 |
| homeostatic | 9dpa | 33.58473353 | 29.6317034 | 31.60821847 | -0.169391913 |
| homeostatic | 9dpa | 73.63131529 | 124.5821468 | 99.10673107 | 0.758395265 |
| homeostatic | 9dpa | 60.56353538 | 36.68167323 | 48.62260431 | -0.72377438 |
| homeostatic | 9dpa | 76.03126645 | 51.33554713 | 63.68340679 | -0.567918418 |
| homeostatic | 9dpa | 53.80395375 | 44.54347482 | 49.17371428 | -0.262268596 |
| homeostatic | 9dpa | 34.28286357 | 67.33200711 | 50.80743534 | 0.974229625 |
| homeostatic | 9dpa | 104.7956369 | 92.1849327 | 98.4902848 | -0.188063867 |
| homeostatic | 9dpa | 37.35623603 | 52.45975415 | 44.90799509 | 0.491411127 |
| homeostatic | 9dpa | 47.18777502 | 43.13252105 | 45.16014804 | -0.11755047 |
| homeostatic | 9dpa | 7375.112324 | 7759.777197 | 7567.44476 | 0.073213994 |
| homeostatic | 9dpa | 331.8894479 | 348.6379572 | 340.2637025 | 0.06783742 |
| homeostatic | 9dpa | 25.16806126 | 9.016195943 | 17.0921286 | -1.47682645 |
| homeostatic | 9dpa | 117.3694218 | 84.1259227 | 100.7476723 | -0.480597807 |
| homeostatic | 9dpa | 21.52181142 | 26.10721756 | 23.81451449 | 0.275226441 |
| homeostatic | 9dpa | 396.9005051 | 259.0789866 | 327.9897459 | -0.615663061 |
| homeostatic | 9dpa | 89.35470366 | 202.6455384 | 146.000121 | 1.181267341 |
| homeostatic | 9dpa | 38.03609264 | 63.77398222 | 50.90503743 | 0.744182853 |
| homeostatic | 9dpa | 170.8312558 | 195.3599768 | 183.0956163 | 0.192167006 |
| homeostatic | 9dpa | 45.75715696 | 16.50230324 | 31.1297301 | -1.473520693 |
| homeostatic | 9dpa | 62.39900431 | 52.06795486 | 57.23347959 | -0.264938829 |
| homeostatic | 9dpa | 25.01237583 | 48.34471145 | 36.67854364 | 0.95061637 |
| homeostatic | 9dpa | 23.4418142 | 18.98901655 | 21.21541537 | -0.303549308 |
| homeostatic | 9dpa | 101.5829296 | 43.45229149 | 72.51761052 | -1.226215344 |
| homeostatic | 9dpa | 250.0323812 | 203.107344 | 226.5698626 | -0.301362266 |

| | | | | | |
|---|---|---|---|---|---|
| homeostatic | 9dpa | 65.73681655 | 87.69609923 | 76.71645789 | 0.413623035 |
| homeostatic | 9dpa | 69.07039299 | 54.95121442 | 62.01080371 | -0.323664692 |
| homeostatic | 9dpa | 68.24970129 | 58.35046176 | 63.30008152 | -0.221369671 |
| homeostatic | 9dpa | 45.75166387 | 49.37848389 | 47.56507388 | 0.099056428 |
| homeostatic | 9dpa | 9.470965344 | 26.35597878 | 17.91347206 | 1.474885952 |
| homeostatic | 9dpa | 29.49676264 | 41.0349038 | 35.26583322 | 0.479678565 |
| homeostatic | 9dpa | 668.5529552 | 646.713742 | 657.6333486 | -0.051020195 |
| homeostatic | 9dpa | 33.07800013 | 22.46474276 | 27.77137144 | -0.562643817 |
| homeostatic | 9dpa | 148.3029583 | 156.500295 | 152.4016266 | 0.083988839 |
| homeostatic | 9dpa | 75.01720121 | 52.4832798 | 63.7502405 | -0.515433888 |
| homeostatic | 9dpa | 40.56275242 | 36.40115468 | 38.48195355 | -0.169243213 |
| homeostatic | 9dpa | 29.32795159 | 15.42767179 | 22.37781169 | -0.928385941 |
| homeostatic | 9dpa | 162.26726 | 175.1064666 | 168.6868633 | 0.107925039 |
| homeostatic | 9dpa | 19.64075689 | 28.28819093 | 23.96447391 | 0.519558881 |
| homeostatic | 9dpa | 13.98094884 | 38.81103538 | 26.39599211 | 1.47185755 |
| homeostatic | 9dpa | 63.5771165 | 85.75124306 | 74.66417978 | 0.429792425 |
| homeostatic | 9dpa | 27.82367748 | 42.40639192 | 35.1150347 | 0.611762947 |
| homeostatic | 9dpa | 847.899302 | 868.8969318 | 858.3981169 | 0.032201705 |
| homeostatic | 9dpa | 813.7154739 | 754.806353 | 784.2609135 | -0.107649757 |
| homeostatic | 9dpa | 43.68950408 | 55.41316192 | 49.551333 | 0.340076257 |
| homeostatic | 9dpa | 37.64735111 | 29.54821232 | 33.59778172 | -0.347838949 |
| homeostatic | 9dpa | 65.06542256 | 44.85314423 | 54.9592834 | -0.531350197 |
| homeostatic | 9dpa | 66.57834033 | 39.75470567 | 53.166523 | -0.741814017 |
| homeostatic | 9dpa | 47.75902759 | 94.193573 | 70.9763003 | 0.979531517 |
| homeostatic | 9dpa | 69.74160781 | 81.63286171 | 75.68723476 | 0.22390313 |
| homeostatic | 9dpa | 17.7707399 | 40.82867056 | 29.29970523 | 1.199384226 |
| homeostatic | 9dpa | 102.5574083 | 145.6790789 | 124.1182436 | 0.505751135 |
| homeostatic | 9dpa | 402.4406105 | 418.5118076 | 410.476209 | 0.055573004 |
| homeostatic | 9dpa | 32.13079038 | 22.66226856 | 27.39652947 | -0.508143262 |
| homeostatic | 9dpa | 60.28863102 | 69.71063436 | 64.99963269 | 0.215170899 |
| homeostatic | 9dpa | 16325.7698 | 15651.46223 | 15988.61601 | -0.060760339 |
| homeostatic | 9dpa | 289.8454987 | 368.4406449 | 329.1430718 | 0.345392905 |
| homeostatic | 9dpa | 428.0644397 | 390.3234393 | 409.1939395 | -0.131051342 |
| homeostatic | 9dpa | 151.9747569 | 157.9160609 | 154.9454089 | 0.058472673 |
| homeostatic | 9dpa | 66.88593859 | 28.54004236 | 47.71299048 | -1.229861233 |
| homeostatic | 9dpa | 59.47482404 | 21.49797185 | 40.48639794 | -1.468145414 |
| homeostatic | 9dpa | 158.1211926 | 170.7494819 | 164.4353372 | 0.106112668 |
| homeostatic | 9dpa | 261.1939716 | 251.4068706 | 256.3004211 | -0.054812933 |
| homeostatic | 9dpa | 25.78037313 | 13.39091862 | 19.58564588 | -0.939087529 |
| homeostatic | 9dpa | 2286.689513 | 2504.072602 | 2395.381058 | 0.130737342 |
| homeostatic | 9dpa | 9.446777175 | 22.27880791 | 15.86279254 | 1.236253459 |
| homeostatic | 9dpa | 64.10057314 | 105.2157034 | 84.65813826 | 0.715360212 |
| homeostatic | 9dpa | 271.5063154 | 283.5213259 | 277.5138206 | 0.058548112 |
| homeostatic | 9dpa | 156.9303401 | 133.5085809 | 145.2194605 | -0.230870439 |
| homeostatic | 9dpa | 45.09836723 | 38.62244272 | 41.86040497 | -0.227716507 |

| | | | | | |
|---|---|---|---|---|---|
| homeostatic | 9dpa | 53.30167918 | 76.70815437 | 65.00491678 | 0.526151752 |
| homeostatic | 9dpa | 803.6162173 | 738.3706589 | 770.9934381 | -0.121451256 |
| homeostatic | 9dpa | 240.4910692 | 358.6979912 | 299.5945302 | 0.57669695 |
| homeostatic | 9dpa | 32.5561191 | 35.88572013 | 34.22091961 | 0.143039437 |
| homeostatic | 9dpa | 27.89163169 | 40.13428583 | 34.01295876 | 0.524294259 |
| homeostatic | 9dpa | 341.5241706 | 384.8950836 | 363.2096271 | 0.171321494 |
| homeostatic | 9dpa | 45.55406408 | 23.73139174 | 34.64272791 | -0.940613441 |
| homeostatic | 9dpa | 489.7749801 | 502.2933163 | 496.0341482 | 0.041419929 |
| homeostatic | 9dpa | 43.52134075 | 120.1783246 | 81.84983265 | 1.464725282 |
| homeostatic | 9dpa | 1674.516534 | 1626.00037 | 1650.258452 | -0.041709243 |
| homeostatic | 9dpa | 64.87339033 | 68.16172371 | 66.51755702 | 0.081858744 |
| homeostatic | 9dpa | 80.95275546 | 73.02867173 | 76.9907136 | -0.158267111 |
| homeostatic | 9dpa | 2729.849014 | 2665.478488 | 2697.663751 | -0.033810917 |
| homeostatic | 9dpa | 64.44181296 | 23.35042957 | 43.89612127 | -1.464727613 |
| homeostatic | 9dpa | 226.4105327 | 233.9912192 | 230.2008759 | 0.050157254 |
| homeostatic | 9dpa | 201.0076924 | 219.6507932 | 210.3292428 | 0.126322026 |
| homeostatic | 9dpa | 69.13742836 | 60.0437461 | 64.59058723 | -0.194473873 |
| homeostatic | 9dpa | 10.8503345 | 29.98542258 | 20.41787854 | 1.466822073 |
| homeostatic | 9dpa | 48.36796924 | 43.07314662 | 45.72055793 | -0.153373096 |
| homeostatic | 9dpa | 35.38024393 | 21.61078508 | 28.49551451 | -0.707558113 |
| homeostatic | 9dpa | 43.78788877 | 15.89110682 | 29.83949779 | -1.464629352 |
| homeostatic | 9dpa | 52.67124659 | 46.26859588 | 49.46992123 | -0.18355202 |
| homeostatic | 9dpa | 68.39933846 | 60.1814342 | 64.29038633 | -0.172694402 |
| homeostatic | 9dpa | 174.4798952 | 166.1061687 | 170.2930319 | -0.063032934 |
| homeostatic | 9dpa | 33.65445261 | 17.65053138 | 25.652492 | -0.926581853 |
| homeostatic | 9dpa | 29.89402213 | 58.16545319 | 44.02973766 | 0.960631538 |
| homeostatic | 9dpa | 76.10892317 | 39.02410575 | 57.56651446 | -0.964666966 |
| homeostatic | 9dpa | 25.77519471 | 33.19343025 | 29.48431248 | 0.365116129 |
| homeostatic | 9dpa | 41.85545669 | 18.12216274 | 29.98880971 | -1.208213753 |
| homeostatic | 9dpa | 23.49965641 | 38.47766262 | 30.98865951 | 0.712146429 |
| homeostatic | 9dpa | 95.98932119 | 87.44776136 | 91.71854127 | -0.13334913 |
| homeostatic | 9dpa | 47.72964916 | 29.01699115 | 38.37332015 | -0.71908151 |
| homeostatic | 9dpa | 68.19386163 | 40.82718571 | 54.51052367 | -0.736615074 |
| homeostatic | 9dpa | 83.98329242 | 51.30566012 | 67.64447627 | -0.709651111 |
| homeostatic | 9dpa | 178.8579076 | 215.1153727 | 196.9866402 | 0.26598778 |
| homeostatic | 9dpa | 287.1893347 | 200.7520643 | 243.9706995 | -0.517313759 |
| homeostatic | 9dpa | 15.95752395 | 30.83066621 | 23.39409508 | 0.949118607 |
| homeostatic | 9dpa | 250.4414406 | 236.7571521 | 243.5992963 | -0.083682016 |
| homeostatic | 9dpa | 16.97103601 | 38.58619049 | 27.77861325 | 1.186224922 |
| homeostatic | 9dpa | 30783.8567 | 30150.9224 | 30467.38955 | -0.029971362 |
| homeostatic | 9dpa | 14.88294554 | 41.04167507 | 27.9623103 | 1.462594303 |
| homeostatic | 9dpa | 174.2037067 | 159.0112799 | 166.6074933 | -0.137690126 |
| homeostatic | 9dpa | 156.9911009 | 133.1481897 | 145.0696453 | -0.237807126 |
| homeostatic | 9dpa | 27.51451899 | 33.48508141 | 30.4998002 | 0.284510858 |
| homeostatic | 9dpa | 80.9509127 | 29.38612011 | 55.1685164 | -1.460504446 |

| | | | | | |
|---|---|---|---|---|---|
| homeostatic | 9dpa | 115.1523838 | 102.5457811 | 108.8490825 | -0.162412415 |
| homeostatic | 9dpa | 27.59083161 | 35.21491799 | 31.4028748 | 0.355722245 |
| homeostatic | 9dpa | 39.43416664 | 45.96510394 | 42.69963529 | 0.22208428 |
| homeostatic | 9dpa | 299.4047814 | 313.7037768 | 306.5542791 | 0.067888124 |
| homeostatic | 9dpa | 208.9390091 | 296.3376533 | 252.6383312 | 0.50376147 |
| homeostatic | 9dpa | 170.0535292 | 182.5693427 | 176.311436 | 0.104888489 |
| homeostatic | 9dpa | 93.7403668 | 157.95571 | 125.8480384 | 0.752880257 |
| homeostatic | 9dpa | 47.42667557 | 24.38741338 | 35.90704447 | -0.959519359 |
| homeostatic | 9dpa | 83.58374515 | 42.83244126 | 63.20809321 | -0.963402238 |
| homeostatic | 9dpa | 547.1597592 | 564.6522618 | 555.9060105 | 0.043507001 |
| homeostatic | 9dpa | 29.61508318 | 32.99671299 | 31.30589808 | 0.136710888 |
| homeostatic | 9dpa | 35.48022623 | 38.4143389 | 36.94728257 | 0.114590089 |
| homeostatic | 9dpa | 28.21174822 | 32.24166612 | 30.22670717 | 0.188488607 |
| homeostatic | 9dpa | 52.09546055 | 27.25886754 | 39.67716404 | -0.936257689 |
| homeostatic | 9dpa | 132.5763656 | 146.8393385 | 139.7078521 | 0.142608041 |
| homeostatic | 9dpa | 146.5184874 | 140.0108647 | 143.2646761 | -0.057632855 |
| homeostatic | 9dpa | 72.99214216 | 67.0154878 | 70.00381498 | -0.122131719 |
| homeostatic | 9dpa | 50.17975294 | 54.23164755 | 52.20570024 | 0.107030941 |
| homeostatic | 9dpa | 131.7760577 | 118.6785726 | 125.2273151 | -0.150410715 |
| homeostatic | 9dpa | 1065.618684 | 1015.765041 | 1040.691862 | -0.07089501 |
| homeostatic | 9dpa | 9.57451437 | 22.65973766 | 16.11712602 | 1.242038623 |
| homeostatic | 9dpa | 78.96477375 | 73.8026099 | 76.38369182 | -0.099437562 |
| homeostatic | 9dpa | 84.92267978 | 140.1121804 | 112.5174301 | 0.721853689 |
| homeostatic | 9dpa | 30.66496023 | 16.09597538 | 23.38046781 | -0.92538609 |
| homeostatic | 9dpa | 81.65688048 | 75.41758652 | 78.5372335 | -0.107253815 |
| homeostatic | 9dpa | 36.90657056 | 13.44632115 | 25.17644586 | -1.459173102 |
| homeostatic | 9dpa | 11.93416984 | 20.04511895 | 15.98964439 | 0.749505753 |
| homeostatic | 9dpa | 34.2262621 | 28.33204279 | 31.27915245 | -0.257329087 |
| homeostatic | 9dpa | 121.0735331 | 115.2095304 | 118.1415317 | -0.077804217 |
| homeostatic | 9dpa | 246.6460262 | 256.835037 | 251.7405316 | 0.05501611 |
| homeostatic | 9dpa | 145.5792084 | 159.5591643 | 152.5691864 | 0.131769422 |
| homeostatic | 9dpa | 1768.66293 | 1710.564134 | 1739.613532 | -0.048748543 |
| homeostatic | 9dpa | 158.9706899 | 140.6286829 | 149.7996864 | -0.178534677 |
| homeostatic | 9dpa | 31.37157768 | 37.83003435 | 34.60080601 | 0.260005163 |
| homeostatic | 9dpa | 63.205049 | 32.11905329 | 47.66205114 | -0.978760454 |
| homeostatic | 9dpa | 27.68107953 | 18.14742091 | 22.91425022 | -0.608806666 |
| homeostatic | 9dpa | 1300.704645 | 1256.148394 | 1278.426519 | -0.051420889 |
| homeostatic | 9dpa | 55.9690524 | 20.36992417 | 38.16948828 | -1.456397283 |
| homeostatic | 9dpa | 72.9970676 | 62.84251759 | 67.9197926 | -0.221857733 |
| homeostatic | 9dpa | 54.42736515 | 19.86388352 | 37.14562433 | -1.45613218 |
| homeostatic | 9dpa | 73.76579281 | 82.43412219 | 78.0999575 | 0.154857323 |
| homeostatic | 9dpa | 19.48734346 | 44.1326176 | 31.80998053 | 1.179731727 |
| homeostatic | 9dpa | 20.2258061 | 28.40607862 | 24.31594236 | 0.493449288 |
| homeostatic | 9dpa | 35.96329607 | 15.59193563 | 25.77761585 | -1.205314225 |
| homeostatic | 9dpa | 30.22982748 | 33.01732382 | 31.62357565 | 0.125521106 |

| | | | | | |
|---|---|---|---|---|---|
| homeostatic | 9dpa | 66.48517777 | 48.2704674 | 57.37782258 | -0.464298015 |
| homeostatic | 9dpa | 168.2441413 | 112.9364892 | 140.5903152 | -0.576395853 |
| homeostatic | 9dpa | 39.82176569 | 47.34718085 | 43.58447327 | 0.257939434 |
| homeostatic | 9dpa | 49.31887842 | 56.10217801 | 52.71052822 | 0.187843606 |
| homeostatic | 9dpa | 30.66008705 | 70.3450629 | 50.50257498 | 1.198053597 |
| homeostatic | 9dpa | 134.4775682 | 151.7438214 | 143.1106948 | 0.173102158 |
| homeostatic | 9dpa | 40.56756077 | 26.32169772 | 33.44462925 | -0.625380998 |
| homeostatic | 9dpa | 22.51019923 | 27.22363208 | 24.86691566 | 0.28435878 |
| homeostatic | 9dpa | 144.5040449 | 52.79227555 | 98.64816023 | -1.452898818 |
| homeostatic | 9dpa | 760.0451983 | 869.8333753 | 814.9392868 | 0.195294954 |
| homeostatic | 9dpa | 56.83022652 | 69.25057745 | 63.04040198 | 0.282685916 |
| homeostatic | 9dpa | 29.23295426 | 26.7265837 | 27.97976898 | -0.138641916 |
| homeostatic | 9dpa | 88.46700144 | 95.97175079 | 92.21937611 | 0.103501189 |
| homeostatic | 9dpa | 253.7536959 | 401.9144867 | 327.8340913 | 0.66320384 |
| homeostatic | 9dpa | 45.19082227 | 87.15036993 | 66.1705961 | 0.947569059 |
| homeostatic | 9dpa | 27.31829515 | 30.69830656 | 29.00830086 | 0.17314482 |
| homeostatic | 9dpa | 76.61195461 | 84.2032964 | 80.40762551 | 0.131459028 |
| homeostatic | 9dpa | 78.51907269 | 74.07555551 | 76.2973141 | -0.076949466 |
| homeostatic | 9dpa | 45.71830243 | 62.08445746 | 53.90137995 | 0.440329347 |
| homeostatic | 9dpa | 324.4584635 | 283.5373659 | 303.9979147 | -0.193402717 |
| homeostatic | 9dpa | 143.0018673 | 137.2061037 | 140.1039855 | -0.062912748 |
| homeostatic | 9dpa | 18.23030137 | 34.34038927 | 26.28534532 | 0.913253529 |
| homeostatic | 9dpa | 551.4417896 | 578.7849343 | 565.113362 | 0.066854185 |
| homeostatic | 9dpa | 457.9037827 | 412.4739886 | 435.1888856 | -0.151219481 |
| homeostatic | 9dpa | 127.9455603 | 104.7935648 | 116.3695625 | -0.285195135 |
| homeostatic | 9dpa | 45.7795978 | 41.12623189 | 43.45291485 | -0.144193064 |
| homeostatic | 9dpa | 25.78834005 | 30.98493228 | 28.38663616 | 0.274534191 |
| homeostatic | 9dpa | 39.42222719 | 35.17769753 | 37.29996236 | -0.144183057 |
| homeostatic | 9dpa | 37.15339138 | 62.78254908 | 49.96797023 | 0.756607672 |
| homeostatic | 9dpa | 173.6908736 | 326.6169267 | 250.1539001 | 0.911068084 |
| homeostatic | 9dpa | 69.07355737 | 89.07992321 | 79.07674029 | 0.367961796 |
| homeostatic | 9dpa | 92.92196119 | 97.12037727 | 95.02116923 | 0.068662324 |
| homeostatic | 9dpa | 138.421184 | 71.31785906 | 104.8695215 | -0.956478598 |
| homeostatic | 9dpa | 8.042695482 | 22.0249989 | 15.03384719 | 1.454522303 |
| homeostatic | 9dpa | 11.9517574 | 20.75721486 | 16.35448613 | 0.80315274 |
| homeostatic | 9dpa | 128.0370088 | 147.9416031 | 137.989306 | 0.212538404 |
| homeostatic | 9dpa | 71.17510739 | 61.06160686 | 66.11835713 | -0.214966908 |
| homeostatic | 9dpa | 28981.61954 | 27324.02317 | 28152.82135 | -0.084903671 |
| homeostatic | 9dpa | 519.7953702 | 508.8993803 | 514.3473753 | -0.031984265 |
| homeostatic | 9dpa | 80.43793959 | 72.65173641 | 76.544838 | -0.15543224 |
| homeostatic | 9dpa | 34.0236005 | 31.169338 | 32.59646925 | -0.135533357 |
| homeostatic | 9dpa | 29.31489273 | 66.16164612 | 47.73826942 | 1.173425291 |
| homeostatic | 9dpa | 400.3985771 | 375.7979143 | 388.0982457 | -0.094000434 |
| homeostatic | 9dpa | 125.776716 | 106.753326 | 116.265021 | -0.234251081 |
| homeostatic | 9dpa | 497.4726085 | 529.3788988 | 513.4257537 | 0.091797684 |

| | | | | | |
|---|---|---|---|---|---|
| homeostatic | 9dpa | 176.2460706 | 194.6871508 | 185.4666107 | 0.141383971 |
| homeostatic | 9dpa | 65.49439007 | 72.34802689 | 68.92120848 | 0.147948336 |
| homeostatic | 9dpa | 19.8878409 | 45.00477504 | 32.44630797 | 1.17851322 |
| homeostatic | 9dpa | 17.78977149 | 34.05120729 | 25.92048939 | 0.938637178 |
| homeostatic | 9dpa | 39.72267702 | 21.21246528 | 30.46757115 | -0.903831032 |
| homeostatic | 9dpa | 20.02844509 | 37.91120882 | 28.96982695 | 0.919490042 |
| homeostatic | 9dpa | 202.5547912 | 235.0031107 | 218.7789509 | 0.212952876 |
| homeostatic | 9dpa | 453.3966461 | 440.1124133 | 446.7545297 | -0.044868054 |
| homeostatic | 9dpa | 90.84495963 | 33.31004429 | 62.07750196 | -1.447491058 |
| homeostatic | 9dpa | 37.17512552 | 29.49810335 | 33.33661444 | -0.333793877 |
| homeostatic | 9dpa | 78.06693328 | 46.41856893 | 62.2427511 | -0.751639446 |
| homeostatic | 9dpa | 33.39166061 | 29.15153384 | 31.27159722 | -0.185235936 |
| homeostatic | 9dpa | 57.36030344 | 50.8524741 | 54.10638877 | -0.177702179 |
| homeostatic | 9dpa | 58.08015506 | 51.44955571 | 54.76485539 | -0.175773775 |
| homeostatic | 9dpa | 59.69773019 | 74.54014606 | 67.11893812 | 0.315492676 |
| homeostatic | 9dpa | 10.37296204 | 28.36848431 | 19.37072318 | 1.449822662 |
| homeostatic | 9dpa | 408.5874177 | 360.6295676 | 384.6084927 | -0.179559127 |
| homeostatic | 9dpa | 61.67501183 | 55.20569661 | 58.44035422 | -0.143323509 |
| homeostatic | 9dpa | 37.86229686 | 44.02522901 | 40.94376294 | 0.212121447 |
| homeostatic | 9dpa | 40.48823383 | 66.68419103 | 53.58621243 | 0.719482845 |
| homeostatic | 9dpa | 29.50014227 | 22.90048643 | 26.20031435 | -0.36739709 |
| homeostatic | 9dpa | 68.32217585 | 35.75795789 | 52.04006687 | -0.934309662 |
| homeostatic | 9dpa | 69.41858528 | 64.00934156 | 66.71396342 | -0.114322286 |
| homeostatic | 9dpa | 59.81814475 | 26.15218282 | 42.98516379 | -1.195469478 |
| homeostatic | 9dpa | 53.56947741 | 36.29616879 | 44.9328231 | -0.561930001 |
| homeostatic | 9dpa | 62.87399666 | 71.2272769 | 67.05063678 | 0.185486032 |
| homeostatic | 9dpa | 95.87527602 | 87.24535085 | 91.56031343 | -0.139758799 |
| homeostatic | 9dpa | 52.40720273 | 61.3948816 | 56.90104217 | 0.221707752 |
| homeostatic | 9dpa | 56.76495032 | 24.87802214 | 40.82148623 | -1.187527379 |
| homeostatic | 9dpa | 41.30991493 | 33.71969711 | 37.51480602 | -0.294366614 |
| homeostatic | 9dpa | 78.02238953 | 34.17852637 | 56.10045795 | -1.189719405 |
| homeostatic | 9dpa | 21.93287622 | 31.51597665 | 26.72442643 | 0.525856893 |
| homeostatic | 9dpa | 103.6066033 | 61.41880675 | 82.51270501 | -0.755028494 |
| homeostatic | 9dpa | 60.02789832 | 66.41800715 | 63.22295274 | 0.147738207 |
| homeostatic | 9dpa | 14.66478253 | 24.96010973 | 19.81244613 | 0.763527471 |
| homeostatic | 9dpa | 32.81494461 | 53.96899769 | 43.39197115 | 0.71896794 |
| homeostatic | 9dpa | 348.4746181 | 335.7135636 | 342.0940908 | -0.054453867 |
| homeostatic | 9dpa | 978.9282117 | 1028.485098 | 1003.706655 | 0.072947438 |
| homeostatic | 9dpa | 80.86301685 | 93.08504555 | 86.9740312 | 0.207394075 |
| homeostatic | 9dpa | 26.39160935 | 49.50560516 | 37.94860725 | 0.909067544 |
| homeostatic | 9dpa | 10.8503345 | 29.54785329 | 20.19909389 | 1.446595943 |
| homeostatic | 9dpa | 27.6279789 | 34.07729021 | 30.85263456 | 0.2936959 |
| homeostatic | 9dpa | 54.46214282 | 90.51720469 | 72.48967375 | 0.732103108 |
| homeostatic | 9dpa | 2693.052239 | 2831.091976 | 2762.072107 | 0.072726629 |
| homeostatic | 9dpa | 92.33805729 | 83.30960602 | 87.82383165 | -0.147577658 |

| | | | | | |
|---|---|---|---|---|---|
| homeostatic | 9dpa | 35.60111991 | 41.19833572 | 38.39972782 | 0.210941438 |
| homeostatic | 9dpa | 687.6086137 | 657.0506143 | 672.329614 | -0.06800248 |
| homeostatic | 9dpa | 99.73339376 | 60.41879334 | 80.07609355 | -0.722664321 |
| homeostatic | 9dpa | 121.5013533 | 129.8748277 | 125.6880905 | 0.089243402 |
| homeostatic | 9dpa | 303.6890227 | 294.5476433 | 299.118333 | -0.041838809 |
| homeostatic | 9dpa | 36.85546135 | 13.52429391 | 25.18987763 | -1.443521845 |
| homeostatic | 9dpa | 42.35249313 | 114.9696553 | 78.66107422 | 1.440861744 |
| homeostatic | 9dpa | 101.573402 | 89.38169445 | 95.47754824 | -0.184384151 |
| homeostatic | 9dpa | 66.6997657 | 47.04660373 | 56.87318472 | -0.50260413 |
| homeostatic | 9dpa | 63.2949263 | 106.483597 | 84.88926164 | 0.750504164 |
| homeostatic | 9dpa | 685.3071972 | 747.3266207 | 716.316909 | 0.126434011 |
| homeostatic | 9dpa | 13.63247155 | 37.04088766 | 25.33667961 | 1.44275865 |
| homeostatic | 9dpa | 164.9897497 | 159.2794208 | 162.1345853 | -0.055941936 |
| homeostatic | 9dpa | 71.44575333 | 58.84990183 | 65.14782758 | -0.276554493 |
| homeostatic | 9dpa | 514.5370467 | 487.4843787 | 501.0107127 | -0.074815778 |
| homeostatic | 9dpa | 807.8185726 | 854.2805372 | 831.0495549 | 0.082790258 |
| homeostatic | 9dpa | 66.57549103 | 92.60975578 | 79.5926234 | 0.476338429 |
| homeostatic | 9dpa | 865.3736139 | 914.6105085 | 889.9920612 | 0.081681393 |
| homeostatic | 9dpa | 141.0585893 | 115.1525379 | 128.1055636 | -0.28990111 |
| homeostatic | 9dpa | 34.99810825 | 24.6257994 | 29.81195382 | -0.502410266 |
| homeostatic | 9dpa | 113.253289 | 126.5906291 | 119.921959 | 0.161693227 |
| homeostatic | 9dpa | 34.84573599 | 67.18406902 | 51.0149025 | 0.946922738 |
| homeostatic | 9dpa | 314.6692559 | 321.9983412 | 318.3337985 | 0.033237212 |
| homeostatic | 9dpa | 42.61934405 | 115.5756181 | 79.09748107 | 1.43870284 |
| homeostatic | 9dpa | 30.95582757 | 18.22717716 | 24.59150237 | -0.771303358 |
| homeostatic | 9dpa | 42.68410783 | 15.73615906 | 29.21013344 | -1.440399452 |
| homeostatic | 9dpa | 64.35812021 | 105.5119573 | 84.93503875 | 0.712795665 |
| homeostatic | 9dpa | 33.98533752 | 12.52079679 | 23.25306715 | -1.44052141 |
| homeostatic | 9dpa | 114.7394502 | 121.1727715 | 117.9561109 | 0.076628529 |
| homeostatic | 9dpa | 53.55093663 | 38.38358446 | 45.96726054 | -0.480379866 |
| homeostatic | 9dpa | 36.16778167 | 97.94765107 | 67.05771637 | 1.437631549 |
| homeostatic | 9dpa | 60.39180191 | 70.11544185 | 65.25362188 | 0.212880964 |
| homeostatic | 9dpa | 32.24929737 | 26.45160102 | 29.3504492 | -0.29133664 |
| homeostatic | 9dpa | 233.7912891 | 299.2923321 | 266.5418106 | 0.35567997 |
| homeostatic | 9dpa | 19.63884625 | 32.39663436 | 26.0177403 | 0.721344979 |
| homeostatic | 9dpa | 39.3182113 | 44.27766011 | 41.79793571 | 0.159358132 |
| homeostatic | 9dpa | 23.47515551 | 14.25934288 | 18.86724919 | -0.711165287 |
| homeostatic | 9dpa | 210.6808786 | 193.4295208 | 202.0551997 | -0.127895795 |
| homeostatic | 9dpa | 37.78725737 | 13.93824548 | 25.86275143 | -1.43868583 |
| homeostatic | 9dpa | 80.69911072 | 56.81824628 | 68.7586785 | -0.502564517 |
| homeostatic | 9dpa | 71.20115716 | 85.13845726 | 78.16980721 | 0.255786383 |
| homeostatic | 9dpa | 27.73626999 | 25.25901951 | 26.49764475 | -0.152468521 |
| homeostatic | 9dpa | 48.30533705 | 62.91468363 | 55.61001034 | 0.382292649 |
| homeostatic | 9dpa | 633.44915 | 554.1224151 | 593.7857825 | -0.192332065 |
| homeostatic | 9dpa | 314.9447923 | 306.5270684 | 310.7359303 | -0.044615622 |

| | | | | | |
|---|---|---|---|---|---|
| homeostatic | 9dpa | 27.82493553 | 36.68971674 | 32.25732613 | 0.39433547 |
| homeostatic | 9dpa | 82.29758089 | 58.47832167 | 70.38795128 | -0.491910287 |
| homeostatic | 9dpa | 60.76200868 | 37.75309872 | 49.2575537 | -0.686144877 |
| homeostatic | 9dpa | 196.6220523 | 187.9805978 | 192.301325 | -0.068955075 |
| homeostatic | 9dpa | 16.64005962 | 45.03009872 | 30.83507917 | 1.436753113 |
| homeostatic | 9dpa | 371.1832584 | 345.6582323 | 358.4207453 | -0.102871173 |
| homeostatic | 9dpa | 55.01596029 | 47.41911434 | 51.21753732 | -0.205694765 |
| homeostatic | 9dpa | 181.6811341 | 193.1018958 | 187.391515 | 0.083293392 |
| homeostatic | 9dpa | 334.4326039 | 353.8737875 | 344.1531957 | 0.085937152 |
| homeostatic | 9dpa | 37.1813079 | 26.44690895 | 31.81410843 | -0.496919352 |
| homeostatic | 9dpa | 151.3158695 | 159.5097312 | 155.4128003 | 0.066825076 |
| homeostatic | 9dpa | 185.7438434 | 172.4238086 | 179.083826 | -0.110746221 |
| homeostatic | 9dpa | 1126.404427 | 1205.279944 | 1165.842185 | 0.098214697 |
| homeostatic | 9dpa | 22.40350695 | 8.268450711 | 15.33597883 | -1.437959211 |
| homeostatic | 9dpa | 41.06691172 | 18.12442898 | 29.59567035 | -1.180576548 |
| homeostatic | 9dpa | 1963.580077 | 2083.561562 | 2023.57082 | 0.085486828 |
| homeostatic | 9dpa | 235.6834412 | 206.7953993 | 221.2394202 | -0.190585643 |
| homeostatic | 9dpa | 95.10890996 | 42.07558107 | 68.59224551 | -1.175303392 |
| homeostatic | 9dpa | 12.4079171 | 23.27370927 | 17.84081318 | 0.907445291 |
| homeostatic | 9dpa | 48.65454241 | 94.60203832 | 71.62829036 | 0.958831307 |
| homeostatic | 9dpa | 445.0578096 | 419.7120224 | 432.384916 | -0.083934186 |
| homeostatic | 9dpa | 112.1259777 | 87.47335351 | 99.7996656 | -0.36064907 |
| homeostatic | 9dpa | 80.90035036 | 77.03609287 | 78.96822161 | -0.075568662 |
| homeostatic | 9dpa | 38.18052031 | 23.40057736 | 30.79054883 | -0.708321606 |
| homeostatic | 9dpa | 63.95195388 | 44.28267302 | 54.11731345 | -0.533766348 |
| homeostatic | 9dpa | 18.97779039 | 13.51962492 | 16.24870765 | -0.476154531 |
| homeostatic | 9dpa | 128.8776237 | 144.4835683 | 136.680596 | 0.159286052 |
| homeostatic | 9dpa | 128.3015682 | 133.6518182 | 130.9766932 | 0.062601358 |
| homeostatic | 9dpa | 82.8391022 | 117.2201278 | 100.029615 | 0.502075361 |
| homeostatic | 9dpa | 18.91996808 | 27.35927957 | 23.13962382 | 0.53683059 |
| homeostatic | 9dpa | 234.6685862 | 222.1482221 | 228.4084042 | -0.074324196 |
| homeostatic | 9dpa | 291.9504775 | 281.4053657 | 286.6779216 | -0.051839144 |
| homeostatic | 9dpa | 15161.51033 | 14649.59078 | 14905.55056 | -0.049661666 |
| homeostatic | 9dpa | 41.82347245 | 21.71888621 | 31.77117933 | -0.944979248 |
| homeostatic | 9dpa | 43.45294854 | 60.78397824 | 52.11846339 | 0.486475656 |
| homeostatic | 9dpa | 41.54278706 | 58.03047234 | 49.7866297 | 0.481241566 |
| homeostatic | 9dpa | 66.87460647 | 96.51600951 | 81.69530799 | 0.529502228 |
| homeostatic | 9dpa | 71.15107757 | 42.52611018 | 56.83859388 | -0.740435793 |
| homeostatic | 9dpa | 21.49271888 | 40.48975595 | 30.99123741 | 0.912828634 |
| homeostatic | 9dpa | 48.62848006 | 18.02044021 | 33.32446014 | -1.432385872 |
| homeostatic | 9dpa | 64.03741698 | 81.15489362 | 72.5961553 | 0.340687848 |
| homeostatic | 9dpa | 33.09569786 | 62.97848387 | 48.03709086 | 0.928359925 |
| homeostatic | 9dpa | 69.04270744 | 73.17343641 | 71.10807192 | 0.081548179 |
| homeostatic | 9dpa | 151.4015563 | 162.4714475 | 156.9365019 | 0.106964601 |
| homeostatic | 9dpa | 171.3471556 | 144.1019275 | 157.7245415 | -0.248040147 |

| | | | | | |
|---|---|---|---|---|---|
| homeostatic | 9dpa | 328.6097647 | 307.5798055 | 318.0947851 | -0.093352199 |
| homeostatic | 9dpa | 347.3944523 | 404.221613 | 375.8080326 | 0.218471568 |
| homeostatic | 9dpa | 21.4778368 | 9.137124615 | 15.30748071 | -1.233973292 |
| homeostatic | 9dpa | 36.13084778 | 13.35732732 | 24.74408755 | -1.432169863 |
| homeostatic | 9dpa | 2055.510855 | 1848.477264 | 1951.994059 | -0.153516816 |
| homeostatic | 9dpa | 33.31754358 | 53.05798946 | 43.18776652 | 0.672297674 |
| homeostatic | 9dpa | 74.81533636 | 45.1208269 | 59.96808163 | -0.728486536 |
| homeostatic | 9dpa | 1945.583781 | 1853.337009 | 1899.460395 | -0.070904822 |
| homeostatic | 9dpa | 108.9949511 | 104.2688078 | 106.6318795 | -0.070449286 |
| homeostatic | 9dpa | 23.14036659 | 19.70946977 | 21.42491818 | -0.244054557 |
| homeostatic | 9dpa | 106.7897957 | 100.2866895 | 103.5382426 | -0.09828676 |
| homeostatic | 9dpa | 361.3728083 | 305.2744105 | 333.3236094 | -0.242086687 |
| homeostatic | 9dpa | 105.7562215 | 74.0146487 | 89.8854351 | -0.514642391 |
| homeostatic | 9dpa | 58.33285302 | 63.48031645 | 60.90658474 | 0.108198968 |
| homeostatic | 9dpa | 53.78216321 | 43.95247508 | 48.86731915 | -0.291262826 |
| homeostatic | 9dpa | 2604.336138 | 2397.854052 | 2501.095095 | -0.119197738 |
| homeostatic | 9dpa | 64.62460685 | 89.77563002 | 77.20011844 | 0.473108944 |
| homeostatic | 9dpa | 32.8562562 | 29.40710681 | 31.13168151 | -0.178801193 |
| homeostatic | 9dpa | 55.1925279 | 50.37834309 | 52.7854355 | -0.121643299 |
| homeostatic | 9dpa | 30.44183374 | 24.57935496 | 27.51059435 | -0.303427055 |
| homeostatic | 9dpa | 42.30749656 | 25.90091406 | 34.10420531 | -0.705943408 |
| homeostatic | 9dpa | 48.42639598 | 42.15469414 | 45.29054506 | -0.204704953 |
| homeostatic | 9dpa | 601.2800364 | 643.3816996 | 622.330868 | 0.098969321 |
| homeostatic | 9dpa | 192.4995642 | 175.4975005 | 183.9985323 | -0.133718975 |
| homeostatic | 9dpa | 66.78957906 | 53.85756238 | 60.32357072 | -0.307095247 |
| homeostatic | 9dpa | 30.6027783 | 27.32806514 | 28.96542172 | -0.160657365 |
| homeostatic | 9dpa | 72.14536176 | 100.4558859 | 86.30062382 | 0.477270862 |
| homeostatic | 9dpa | 10.81603875 | 29.10642795 | 19.96123335 | 1.429872494 |
| homeostatic | 9dpa | 127.2355687 | 120.0047094 | 123.620139 | -0.088319352 |
| homeostatic | 9dpa | 133.8984171 | 94.71005965 | 114.3042384 | -0.500281333 |
| homeostatic | 9dpa | 114.3657119 | 81.25812179 | 97.81191686 | -0.493540699 |
| homeostatic | 9dpa | 81.0830579 | 73.52465963 | 77.30385876 | -0.145854005 |
| homeostatic | 9dpa | 300.4084744 | 375.3916905 | 337.9000824 | 0.322116175 |
| homeostatic | 9dpa | 117.0471145 | 112.2019832 | 114.6245488 | -0.062054986 |
| homeostatic | 9dpa | 25.64351124 | 17.99032774 | 21.81691949 | -0.503995612 |
| homeostatic | 9dpa | 326.3585995 | 353.4071242 | 339.8828619 | 0.115901373 |
| homeostatic | 9dpa | 46.46302726 | 52.19544027 | 49.32923377 | 0.170663053 |
| homeostatic | 9dpa | 38.57544615 | 54.08451224 | 46.3299792 | 0.485392683 |
| homeostatic | 9dpa | 56.51432454 | 72.88761124 | 64.70096789 | 0.365561469 |
| homeostatic | 9dpa | 26.06629507 | 30.57052567 | 28.31841037 | 0.210141561 |
| homeostatic | 9dpa | 70.13820865 | 66.21838766 | 68.17829816 | -0.091206017 |
| homeostatic | 9dpa | 71.95048653 | 81.59403645 | 76.77226149 | 0.171753547 |
| homeostatic | 9dpa | 446.9476983 | 395.2385503 | 421.0931243 | -0.179336736 |
| homeostatic | 9dpa | 141.6594001 | 133.4435145 | 137.5514573 | -0.086796802 |
| homeostatic | 9dpa | 62.80898678 | 84.18880601 | 73.49889639 | 0.421200155 |

| | | | | | |
|---|---|---|---|---|---|
| homeostatic | 9dpa | 39.00658452 | 43.53406587 | 41.27032519 | 0.15506273 |
| homeostatic | 9dpa | 198.2332034 | 205.8900716 | 202.0616375 | 0.06017077 |
| homeostatic | 9dpa | 198.2332034 | 205.8900716 | 202.0616375 | 0.06017077 |
| homeostatic | 9dpa | 51.95556614 | 35.99008074 | 43.97282344 | -0.525844732 |
| homeostatic | 9dpa | 985.7363327 | 949.8139225 | 967.7751276 | -0.05388376 |
| homeostatic | 9dpa | 29.17015929 | 15.40053382 | 22.28534656 | -0.921748233 |
| homeostatic | 9dpa | 148.5923516 | 134.7608311 | 141.6765913 | -0.144585857 |
| homeostatic | 9dpa | 59.47793518 | 97.48729874 | 78.48261696 | 0.713582442 |
| homeostatic | 9dpa | 33.43522241 | 41.05297891 | 37.24410066 | 0.29345736 |
| homeostatic | 9dpa | 375.8247088 | 352.1122233 | 363.968466 | -0.0966092 |
| homeostatic | 9dpa | 54.73005801 | 69.08785863 | 61.90895832 | 0.33081435 |
| homeostatic | 9dpa | 29.51320884 | 33.36333695 | 31.4382729 | 0.185002335 |
| homeostatic | 9dpa | 739.6066089 | 705.2836361 | 722.4451225 | -0.068827703 |
| homeostatic | 9dpa | 55.5420649 | 51.03436474 | 53.28821482 | -0.113568855 |
| homeostatic | 9dpa | 25.89080688 | 9.644742649 | 17.76777477 | -1.425764771 |
| homeostatic | 9dpa | 379.6516019 | 333.9498528 | 356.8007274 | -0.183245442 |
| homeostatic | 9dpa | 667.6492292 | 681.9721654 | 674.8106973 | 0.031588634 |
| homeostatic | 9dpa | 33.26378353 | 20.9668181 | 27.11530082 | -0.661600584 |
| homeostatic | 9dpa | 97.60311087 | 101.9328782 | 99.76799452 | 0.061418037 |
| homeostatic | 9dpa | 50.43391965 | 30.41666223 | 40.42529094 | -0.730037276 |
| homeostatic | 9dpa | 180.8281715 | 109.6280339 | 145.2281027 | -0.721822396 |
| homeostatic | 9dpa | 103.5149397 | 72.41421323 | 87.96457649 | -0.517538026 |
| homeostatic | 9dpa | 93.24640496 | 64.28697683 | 78.7666909 | -0.538805661 |
| homeostatic | 9dpa | 224.3244707 | 157.7544789 | 191.0394748 | -0.508320733 |
| homeostatic | 9dpa | 34.85407344 | 29.53599203 | 32.19503274 | -0.233608823 |
| homeostatic | 9dpa | 77.88915506 | 83.27705557 | 80.58310531 | 0.084001886 |
| homeostatic | 9dpa | 38.04034788 | 20.28430876 | 29.16232832 | -0.90967193 |
| homeostatic | 9dpa | 4093.429267 | 3869.357427 | 3981.393347 | -0.080854641 |
| homeostatic | 9dpa | 31.57169505 | 16.68448612 | 24.12809059 | -0.918435631 |
| homeostatic | 9dpa | 188.8662465 | 175.6902918 | 182.2782692 | -0.111343975 |
| homeostatic | 9dpa | 104.6319227 | 86.83892203 | 95.73542236 | -0.266392271 |
| homeostatic | 9dpa | 111.5473525 | 67.15647893 | 89.35191571 | -0.731346675 |
| homeostatic | 9dpa | 16.13023925 | 38.03413456 | 27.0821869 | 1.237140414 |
| homeostatic | 9dpa | 300.6187486 | 347.3830657 | 324.0009072 | 0.209193372 |
| homeostatic | 9dpa | 62.35245372 | 67.35135298 | 64.85190335 | 0.111596686 |
| homeostatic | 9dpa | 26.50206187 | 14.30766488 | 20.40486338 | -0.886112711 |
| homeostatic | 9dpa | 117.2513768 | 99.14337237 | 108.1973746 | -0.23729594 |
| homeostatic | 9dpa | 59.94378664 | 26.49805027 | 43.22091845 | -1.177333379 |
| homeostatic | 9dpa | 176.3773281 | 170.8317445 | 173.6045363 | -0.053851189 |
| homeostatic | 9dpa | 39.82666865 | 27.61451304 | 33.72059085 | -0.525307523 |
| homeostatic | 9dpa | 35.09341395 | 30.14384065 | 32.6186273 | -0.215967855 |
| homeostatic | 9dpa | 514.2790797 | 448.286705 | 481.2828924 | -0.19695047 |
| homeostatic | 9dpa | 9487.222685 | 9909.364296 | 9698.29349 | 0.063001398 |
| homeostatic | 9dpa | 26.87652218 | 32.98885858 | 29.93269038 | 0.28962152 |
| homeostatic | 9dpa | 40.63793044 | 58.3790997 | 49.50851507 | 0.521296797 |

| | | | | | |
|---|---|---|---|---|---|
| homeostatic | 9dpa | 323.7527234 | 289.9212704 | 306.8369969 | -0.159242653 |
| homeostatic | 9dpa | 42.51319639 | 31.05174537 | 36.78247088 | -0.451316141 |
| homeostatic | 9dpa | 14.44512821 | 32.49328255 | 23.46920538 | 1.171063603 |
| homeostatic | 9dpa | 85.10766517 | 97.34929944 | 91.2284823 | 0.19187025 |
| homeostatic | 9dpa | 330.6066468 | 214.7446835 | 272.6756651 | -0.622742432 |
| homeostatic | 9dpa | 16.47431724 | 31.07811911 | 23.77621818 | 0.914763448 |
| homeostatic | 9dpa | 1363.348075 | 1194.332335 | 1278.840205 | -0.190438304 |
| homeostatic | 9dpa | 13197.77719 | 13775.37059 | 13486.57389 | 0.061843712 |
| homeostatic | 9dpa | 9.737479679 | 26.069572 | 17.90352584 | 1.421096669 |
| homeostatic | 9dpa | 55.9864401 | 38.3726346 | 47.17953735 | -0.545584249 |
| homeostatic | 9dpa | 33.55046451 | 40.34784412 | 36.94915432 | 0.261039158 |
| homeostatic | 9dpa | 205.2326686 | 91.89217593 | 148.5624222 | -1.159824191 |
| homeostatic | 9dpa | 145.198113 | 135.8218231 | 140.509968 | -0.091621224 |
| homeostatic | 9dpa | 203.7211601 | 212.3943032 | 208.0577316 | 0.05479715 |
| homeostatic | 9dpa | 30.32679215 | 25.79847183 | 28.06263199 | -0.217872063 |
| homeostatic | 9dpa | 32.50249893 | 20.05176578 | 26.27713236 | -0.699733066 |
| homeostatic | 9dpa | 140.0995207 | 130.4314485 | 135.2654846 | -0.103787497 |
| homeostatic | 9dpa | 83.95964753 | 68.41404503 | 76.18684628 | -0.295176681 |
| homeostatic | 9dpa | 90.55835098 | 131.7079952 | 111.1331731 | 0.54158591 |
| homeostatic | 9dpa | 30.08166213 | 35.9308243 | 33.00624321 | 0.246681593 |
| homeostatic | 9dpa | 11.65261153 | 21.70993182 | 16.68127167 | 0.89659491 |
| homeostatic | 9dpa | 1698.09447 | 1648.387494 | 1673.240982 | -0.042217712 |
| homeostatic | 9dpa | 430.8482938 | 414.1356001 | 422.4919469 | -0.05794966 |
| homeostatic | 9dpa | 1492.36168 | 1439.309075 | 1465.835378 | -0.051138927 |
| homeostatic | 9dpa | 43.11559768 | 22.86918963 | 32.99239365 | -0.914144881 |
| homeostatic | 9dpa | 40.73093159 | 21.62029932 | 31.17561545 | -0.913832964 |
| homeostatic | 9dpa | 253.1166685 | 240.0928538 | 246.6047612 | -0.078599998 |
| homeostatic | 9dpa | 190.2990783 | 181.3530676 | 185.826073 | -0.073295707 |
| homeostatic | 9dpa | 38.14902223 | 34.40583068 | 36.27742646 | -0.138109773 |
| homeostatic | 9dpa | 101.5563214 | 92.01324646 | 96.78478392 | -0.145919278 |
| homeostatic | 9dpa | 85.29483024 | 96.61431103 | 90.95457063 | 0.174697257 |
| homeostatic | 9dpa | 11.04945957 | 24.9503994 | 17.99992948 | 1.172184819 |
| homeostatic | 9dpa | 40.22127841 | 32.19221449 | 36.20674645 | -0.3245258 |
| homeostatic | 9dpa | 57.30384662 | 49.57620051 | 53.44002357 | -0.206269947 |
| homeostatic | 9dpa | 253.7428515 | 260.2559632 | 256.9994073 | 0.041589533 |
| homeostatic | 9dpa | 30.71468999 | 13.69126051 | 22.20297525 | -1.161059307 |
| homeostatic | 9dpa | 18.00840089 | 25.01059384 | 21.50949737 | 0.476840991 |
| homeostatic | 9dpa | 26.53625018 | 16.69635603 | 21.6163031 | -0.665128876 |
| homeostatic | 9dpa | 37.38148938 | 44.71539148 | 41.04844043 | 0.269202546 |
| homeostatic | 9dpa | 17.39860194 | 32.49148906 | 24.9450455 | 0.902378932 |
| homeostatic | 9dpa | 50.80758266 | 19.03419143 | 34.92088705 | -1.414060741 |
| homeostatic | 9dpa | 24.73126949 | 29.65216484 | 27.19171717 | 0.272053037 |
| homeostatic | 9dpa | 20.23577998 | 26.0634913 | 23.14963564 | 0.373082488 |
| homeostatic | 9dpa | 111.2196514 | 100.2112246 | 105.715438 | -0.156324818 |
| homeostatic | 9dpa | 67.59048825 | 78.55032048 | 73.07040437 | 0.216083482 |

| | | | | | |
|---|---|---|---|---|---|
| homeostatic | 9dpa | 66.29328029 | 107.0961278 | 86.69470405 | 0.692476765 |
| homeostatic | 9dpa | 1172.603752 | 1097.932678 | 1135.268215 | -0.096029665 |
| homeostatic | 9dpa | 597.7431124 | 640.959537 | 619.3513247 | 0.103108306 |
| homeostatic | 9dpa | 92.53041408 | 79.13896784 | 85.83469096 | -0.22147308 |
| homeostatic | 9dpa | 360.8404266 | 370.0740249 | 365.4572258 | 0.034471373 |
| homeostatic | 9dpa | 118.9372687 | 44.73980805 | 81.83853837 | -1.411093611 |
| homeostatic | 9dpa | 78.32498098 | 86.25983443 | 82.2924077 | 0.147077858 |
| homeostatic | 9dpa | 639.4871873 | 597.9393922 | 618.7132898 | -0.098519224 |
| homeostatic | 9dpa | 95.07581452 | 35.73085059 | 65.40333255 | -1.410750388 |
| homeostatic | 9dpa | 27.94132675 | 39.28095267 | 33.61113971 | 0.4920519 |
| homeostatic | 9dpa | 27.94132675 | 39.28095267 | 33.61113971 | 0.4920519 |
| homeostatic | 9dpa | 27.94132675 | 39.28095267 | 33.61113971 | 0.4920519 |
| homeostatic | 9dpa | 288.6242408 | 207.8329426 | 248.2285917 | -0.473102028 |
| homeostatic | 9dpa | 491.7231125 | 518.5076205 | 505.1153665 | 0.072854467 |
| homeostatic | 9dpa | 23.83781883 | 38.26299205 | 31.05040544 | 0.683609918 |
| homeostatic | 9dpa | 139.413356 | 52.4802395 | 95.94679776 | -1.409538068 |
| homeostatic | 9dpa | 36.24559588 | 22.1830111 | 29.21430349 | -0.704916045 |
| homeostatic | 9dpa | 51983.26696 | 48305.58436 | 50144.42566 | -0.105867044 |
| homeostatic | 9dpa | 41.0252853 | 21.57334664 | 31.29931597 | -0.929957363 |
| homeostatic | 9dpa | 70.48066859 | 66.49926747 | 68.48996803 | -0.082934669 |
| homeostatic | 9dpa | 84.86165519 | 80.01411659 | 82.43788589 | -0.076462646 |
| homeostatic | 9dpa | 195.8774867 | 234.4060014 | 215.141744 | 0.258581578 |
| homeostatic | 9dpa | 92.10712247 | 81.02754698 | 86.56733473 | -0.183229641 |
| homeostatic | 9dpa | 56.03449575 | 47.64074534 | 51.83762055 | -0.227140187 |
| homeostatic | 9dpa | 492.2781793 | 513.8168578 | 503.0475185 | 0.06255252 |
| homeostatic | 9dpa | 119.4112906 | 138.5302923 | 128.9707915 | 0.214656048 |
| homeostatic | 9dpa | 98.75322431 | 88.20851125 | 93.48086778 | -0.165776321 |
| homeostatic | 9dpa | 18.43913916 | 8.032209262 | 13.23567421 | -1.198602766 |
| homeostatic | 9dpa | 15.55944307 | 34.332849 | 24.94614603 | 1.140217016 |
| homeostatic | 9dpa | 458.8983245 | 412.2673429 | 435.5828337 | -0.154467861 |
| homeostatic | 9dpa | 44.9334274 | 52.98768383 | 48.96055561 | 0.228317553 |
| homeostatic | 9dpa | 34.60955687 | 39.65015636 | 37.12985662 | 0.208242729 |
| homeostatic | 9dpa | 34.96771475 | 15.59193563 | 25.27982519 | -1.164679384 |
| homeostatic | 9dpa | 16.93584711 | 21.49083331 | 19.21334021 | 0.334905716 |
| homeostatic | 9dpa | 18.44801848 | 34.77862014 | 26.61331931 | 0.914574467 |
| homeostatic | 9dpa | 17.4720626 | 46.34577185 | 31.90891722 | 1.407856978 |
| homeostatic | 9dpa | 28.24223533 | 10.6308652 | 19.43655026 | -1.409233833 |
| homeostatic | 9dpa | 141.4429963 | 135.5509163 | 138.4969563 | -0.061228143 |
| homeostatic | 9dpa | 25.27571741 | 35.43656724 | 30.35614233 | 0.486648879 |
| homeostatic | 9dpa | 275.701763 | 290.6123553 | 283.1570592 | 0.078045556 |
| homeostatic | 9dpa | 171.6545779 | 145.7210466 | 158.6878122 | -0.234266988 |
| homeostatic | 9dpa | 548.6202183 | 514.9813645 | 531.8007914 | -0.089680713 |
| homeostatic | 9dpa | 57.10382928 | 66.72458606 | 61.91420767 | 0.22517621 |
| homeostatic | 9dpa | 289.5897157 | 328.1678828 | 308.8787992 | 0.178226832 |
| homeostatic | 9dpa | 118.9650856 | 176.7675913 | 147.8663384 | 0.570165106 |

| | | | | | |
|---|---|---|---|---|---|
| homeostatic | 9dpa | 90.72786189 | 95.76629332 | 93.2470776 | 0.073335646 |
| homeostatic | 9dpa | 1566.831466 | 1671.520988 | 1619.176227 | 0.09358841 |
| homeostatic | 9dpa | 442.1781183 | 395.8411282 | 419.0096233 | -0.159847338 |
| homeostatic | 9dpa | 1416.617297 | 1308.480599 | 1362.548948 | -0.115200466 |
| homeostatic | 9dpa | 2987.921252 | 2910.420153 | 2949.170702 | -0.03708455 |
| homeostatic | 9dpa | 22.23098493 | 8.348329577 | 15.28965725 | -1.408340625 |
| homeostatic | 9dpa | 34.32704501 | 30.40177859 | 32.3644118 | -0.17466653 |
| homeostatic | 9dpa | 26.72310157 | 22.67125942 | 24.6971805 | -0.232330597 |
| homeostatic | 9dpa | 9.152032789 | 24.24424202 | 16.6981374 | 1.407497998 |
| homeostatic | 9dpa | 52.58766299 | 61.49691443 | 57.04228871 | 0.224393346 |
| homeostatic | 9dpa | 24.94517108 | 35.27639162 | 30.11078135 | 0.502790166 |
| homeostatic | 9dpa | 331.0273596 | 221.343402 | 276.1853808 | -0.580688935 |
| homeostatic | 9dpa | 42.18686704 | 22.68702415 | 32.43694559 | -0.897885315 |
| homeostatic | 9dpa | 22.23137732 | 32.61495699 | 27.42316715 | 0.553294493 |
| homeostatic | 9dpa | 93.18108574 | 66.1317967 | 79.65644122 | -0.491641268 |
| homeostatic | 9dpa | 64.79610001 | 92.749402 | 78.77275101 | 0.517610629 |
| homeostatic | 9dpa | 18.49619896 | 30.45563752 | 24.47591824 | 0.719132701 |
| homeostatic | 9dpa | 34.70740092 | 31.55848967 | 33.13294529 | -0.157449937 |
| homeostatic | 9dpa | 67.47859511 | 61.7344103 | 64.6065027 | -0.122645175 |
| homeostatic | 9dpa | 93.30139133 | 87.82499657 | 90.56319395 | -0.094135144 |
| homeostatic | 9dpa | 13.80200372 | 30.76265735 | 22.28233054 | 1.157172643 |
| homeostatic | 9dpa | 28.64894051 | 15.25213021 | 21.95053536 | -0.910357688 |
| homeostatic | 9dpa | 70.21143253 | 63.6431694 | 66.92730097 | -0.149477505 |
| homeostatic | 9dpa | 68.73829996 | 72.30976659 | 70.52403327 | 0.075749585 |
| homeostatic | 9dpa | 35.31637719 | 38.58865408 | 36.95251564 | 0.131009595 |
| homeostatic | 9dpa | 966.29519 | 919.0178587 | 942.6565243 | -0.072856343 |
| homeostatic | 9dpa | 69.01518891 | 79.06346049 | 74.0393247 | 0.187876045 |
| homeostatic | 9dpa | 32.61246606 | 49.136929 | 40.87469753 | 0.592308139 |
| homeostatic | 9dpa | 95.71737647 | 138.9372202 | 117.3272983 | 0.538035245 |
| homeostatic | 9dpa | 37.38213255 | 24.76654494 | 31.07433875 | -0.599215679 |
| homeostatic | 9dpa | 43.33538464 | 69.71883039 | 56.52710751 | 0.687076918 |
| homeostatic | 9dpa | 896.520509 | 956.0859711 | 926.3032401 | 0.094213524 |
| homeostatic | 9dpa | 422.6290825 | 282.4951621 | 352.5621223 | -0.58082279 |
| homeostatic | 9dpa | 32.57313766 | 45.45889777 | 39.01601771 | 0.479511881 |
| homeostatic | 9dpa | 28.23476483 | 33.66773988 | 30.95125235 | 0.247230751 |
| homeostatic | 9dpa | 39.68339477 | 33.88269646 | 36.78304562 | -0.229507601 |
| homeostatic | 9dpa | 246.1412718 | 300.9500847 | 273.5456782 | 0.288872967 |
| homeostatic | 9dpa | 281.7609146 | 315.0590278 | 298.4099712 | 0.159489002 |
| homeostatic | 9dpa | 550.7565957 | 448.0643375 | 499.4104666 | -0.297016364 |
| homeostatic | 9dpa | 161.6728497 | 147.2214955 | 154.4471726 | -0.140218278 |
| homeostatic | 9dpa | 12.44346978 | 23.42787462 | 17.9356722 | 0.912370957 |
| homeostatic | 9dpa | 197.0603169 | 208.3467263 | 202.7035216 | 0.082481615 |
| homeostatic | 9dpa | 155.9174718 | 127.8668712 | 141.8921715 | -0.287398767 |
| homeostatic | 9dpa | 51.97759947 | 31.11360068 | 41.54560008 | -0.740526709 |
| homeostatic | 9dpa | 98.83722808 | 61.66862993 | 80.252929 | -0.680032732 |

| | | | | | |
|---|---|---|---|---|---|
| homeostatic | 9dpa | 6.755612401 | 17.89562579 | 12.3256191 | 1.405225607 |
| homeostatic | 9dpa | 36.96460952 | 16.46847259 | 26.71654106 | -1.166141222 |
| homeostatic | 9dpa | 88.55808887 | 72.62541415 | 80.59175151 | -0.284792795 |
| homeostatic | 9dpa | 709.0925718 | 733.5662194 | 721.3293956 | 0.045765289 |
| homeostatic | 9dpa | 1301.244483 | 1333.267166 | 1317.255825 | 0.037014319 |
| homeostatic | 9dpa | 144.4056803 | 127.5331805 | 135.9694304 | -0.178076671 |
| homeostatic | 9dpa | 29.60189686 | 40.71063694 | 35.1562669 | 0.457301295 |
| homeostatic | 9dpa | 64.68106802 | 78.64953354 | 71.66530078 | 0.283162785 |
| homeostatic | 9dpa | 477.6132029 | 312.4806496 | 395.0469262 | -0.612368173 |
| homeostatic | 9dpa | 839.6030355 | 809.5423063 | 824.5726709 | -0.055559982 |
| homeostatic | 9dpa | 35.68431961 | 40.68973457 | 38.18702709 | 0.184518057 |
| homeostatic | 9dpa | 9.152032789 | 24.15739959 | 16.65471619 | 1.402343611 |
| homeostatic | 9dpa | 37.64884064 | 45.81322096 | 41.7310308 | 0.289888706 |
| homeostatic | 9dpa | 109.8206976 | 129.4048038 | 119.6127507 | 0.240113817 |
| homeostatic | 9dpa | 38.38901016 | 17.31793099 | 27.85347058 | -1.149403613 |
| homeostatic | 9dpa | 589.2453531 | 604.8009386 | 597.0231458 | 0.03591035 |
| homeostatic | 9dpa | 95.31417273 | 77.40021099 | 86.35719186 | -0.303840803 |
| homeostatic | 9dpa | 69.29327175 | 62.36206696 | 65.82766936 | -0.15221317 |
| homeostatic | 9dpa | 284.20653 | 297.2582391 | 290.7323846 | 0.059977348 |
| homeostatic | 9dpa | 89.7872737 | 79.07390028 | 84.43058699 | -0.173518166 |
| homeostatic | 9dpa | 31.86755519 | 27.17419487 | 29.52087503 | -0.230408384 |
| homeostatic | 9dpa | 13.63247155 | 35.94149664 | 24.78698409 | 1.399197891 |
| homeostatic | 9dpa | 47.55802394 | 28.56910002 | 38.06356198 | -0.731257241 |
| homeostatic | 9dpa | 42.43465139 | 36.0085723 | 39.22161184 | -0.221634818 |
| homeostatic | 9dpa | 125.092737 | 118.442877 | 121.767807 | -0.071982563 |
| homeostatic | 9dpa | 19.90954323 | 31.67642502 | 25.79298412 | 0.668244154 |
| homeostatic | 9dpa | 29.94286333 | 18.00043482 | 23.97164908 | -0.733471172 |
| homeostatic | 9dpa | 93.52292296 | 110.8372389 | 102.1800809 | 0.244262455 |
| homeostatic | 9dpa | 456.6778325 | 430.1353598 | 443.4065962 | -0.088081853 |
| homeostatic | 9dpa | 31.35126686 | 16.54043609 | 23.94585147 | -0.920603792 |
| homeostatic | 9dpa | 156.2902249 | 179.5709152 | 167.9305701 | 0.199413277 |
| homeostatic | 9dpa | 291.8620236 | 310.3372703 | 301.099647 | 0.087991174 |
| homeostatic | 9dpa | 113.2442402 | 120.2316633 | 116.7379518 | 0.073470061 |
| homeostatic | 9dpa | 69.08889176 | 47.57150457 | 58.33019817 | -0.539027507 |
| homeostatic | 9dpa | 553.5578634 | 525.6765935 | 539.6172284 | -0.072951331 |
| homeostatic | 9dpa | 111.1500782 | 89.04252882 | 100.0963035 | -0.317094244 |
| homeostatic | 9dpa | 66.93540041 | 61.62149038 | 64.27844539 | -0.124997883 |
| homeostatic | 9dpa | 18.64031824 | 49.0480448 | 33.84418152 | 1.396236228 |
| homeostatic | 9dpa | 159.7162369 | 142.4154584 | 151.0658476 | -0.165742879 |
| homeostatic | 9dpa | 79.63674102 | 48.38523292 | 64.01098697 | -0.718641544 |
| homeostatic | 9dpa | 37.15859354 | 31.51919859 | 34.33889607 | -0.244790247 |
| homeostatic | 9dpa | 64.63989557 | 72.73277227 | 68.68633392 | 0.162666105 |
| homeostatic | 9dpa | 246.7052585 | 220.4026529 | 233.5539557 | -0.160943462 |
| homeostatic | 9dpa | 8.574431124 | 19.81697721 | 14.19570417 | 1.206785433 |
| homeostatic | 9dpa | 126.6658179 | 117.169759 | 121.9177884 | -0.117601167 |

| | | | | | |
|---|---|---|---|---|---|
| homeostatic | 9dpa | 85.64174618 | 92.91530684 | 89.27852651 | 0.115274847 |
| homeostatic | 9dpa | 27.11147256 | 12.18856118 | 19.65001687 | -1.148377536 |
| homeostatic | 9dpa | 48.16986737 | 40.00756172 | 44.08871454 | -0.2702826 |
| homeostatic | 9dpa | 203.0949696 | 195.618068 | 199.3565188 | -0.046221717 |
| homeostatic | 9dpa | 14.12089424 | 23.15806322 | 18.63947873 | 0.709870822 |
| homeostatic | 9dpa | 4637.029815 | 4827.584297 | 4732.307056 | 0.058420842 |
| homeostatic | 9dpa | 263.908554 | 283.3929113 | 273.6507327 | 0.101817173 |
| homeostatic | 9dpa | 28.84126833 | 53.86022654 | 41.35074744 | 0.900674688 |
| homeostatic | 9dpa | 2585.334874 | 2648.438901 | 2616.886887 | 0.035073796 |
| homeostatic | 9dpa | 35.30763858 | 13.44632115 | 24.37697987 | -1.395255775 |
| homeostatic | 9dpa | 11.69240608 | 26.10122383 | 18.89681495 | 1.157892809 |
| homeostatic | 9dpa | 15557.26446 | 15076.44144 | 15316.85295 | -0.045200748 |
| homeostatic | 9dpa | 186.3910295 | 133.5246633 | 159.9578464 | -0.481813084 |
| homeostatic | 9dpa | 23.49750721 | 28.79830238 | 26.14790479 | 0.292816455 |
| homeostatic | 9dpa | 12.79783044 | 33.64566953 | 23.22174998 | 1.395256913 |
| homeostatic | 9dpa | 43.78873158 | 36.98490727 | 40.38681942 | -0.239713117 |
| homeostatic | 9dpa | 163.4766919 | 148.5741365 | 156.0254142 | -0.135297872 |
| homeostatic | 9dpa | 37.88327124 | 17.19755893 | 27.54041508 | -1.135734648 |
| homeostatic | 9dpa | 30.1497874 | 48.58659636 | 39.36819188 | 0.687817181 |
| homeostatic | 9dpa | 33.49274094 | 17.65121503 | 25.57197798 | -0.92336305 |
| homeostatic | 9dpa | 185.8709393 | 213.7853121 | 199.8281257 | 0.199938497 |
| homeostatic | 9dpa | 54.45281299 | 79.37678291 | 66.91479795 | 0.541754278 |
| homeostatic | 9dpa | 5399.157413 | 5251.640425 | 5325.398919 | -0.039548034 |
| homeostatic | 9dpa | 160.6088621 | 190.91899 | 175.7639261 | 0.249813458 |
| homeostatic | 9dpa | 96.9968721 | 106.958881 | 101.9778766 | 0.142770454 |
| homeostatic | 9dpa | 140.1233955 | 123.5895074 | 131.8564514 | -0.177308945 |
| homeostatic | 9dpa | 34.39921241 | 31.01555174 | 32.70738208 | -0.151917132 |
| homeostatic | 9dpa | 26.77462682 | 23.78862029 | 25.28162356 | -0.190151424 |
| homeostatic | 9dpa | 27.72740969 | 16.34127265 | 22.03434117 | -0.757424083 |
| homeostatic | 9dpa | 44.47405696 | 27.58769332 | 36.03087514 | -0.689857376 |
| homeostatic | 9dpa | 1375.41417 | 1340.119159 | 1357.766665 | -0.035463512 |
| homeostatic | 9dpa | 492.7810635 | 604.82827 | 548.8046667 | 0.295132168 |
| homeostatic | 9dpa | 16.65221966 | 27.34730358 | 21.99976162 | 0.711506942 |
| homeostatic | 9dpa | 33.05469842 | 28.98147745 | 31.01808793 | -0.201190674 |
| homeostatic | 9dpa | 80.30891902 | 174.9967101 | 127.6528146 | 1.123178909 |
| homeostatic | 9dpa | 454.6886094 | 474.7242322 | 464.7064208 | 0.061175751 |
| homeostatic | 9dpa | 65.47747404 | 171.597805 | 118.5376395 | 1.389964704 |
| homeostatic | 9dpa | 65.47747404 | 171.597805 | 118.5376395 | 1.389964704 |
| homeostatic | 9dpa | 24.82402878 | 34.6341733 | 29.72910104 | 0.478056952 |
| homeostatic | 9dpa | 902.6525221 | 966.9146409 | 934.7835815 | 0.100408604 |
| homeostatic | 9dpa | 595.3804227 | 545.4554927 | 570.4179577 | -0.12695111 |
| homeostatic | 9dpa | 229.352513 | 263.8464983 | 246.5995057 | 0.200095536 |
| homeostatic | 9dpa | 31.45510347 | 22.64636422 | 27.05073384 | -0.475257377 |
| homeostatic | 9dpa | 24.92207135 | 45.6539215 | 35.28799643 | 0.872828483 |
| homeostatic | 9dpa | 42.61538088 | 35.37834426 | 38.99686257 | -0.259818498 |

| | | | | | |
|---|---|---|---|---|---|
| homeostatic | 9dpa | 46.87953941 | 38.63034579 | 42.7549426 | -0.276423537 |
| homeostatic | 9dpa | 148.3841894 | 129.3577806 | 138.870985 | -0.197642991 |
| homeostatic | 9dpa | 33.63917161 | 53.79164509 | 43.71540835 | 0.675374208 |
| homeostatic | 9dpa | 48.97072729 | 57.78763501 | 53.37918115 | 0.236224145 |
| homeostatic | 9dpa | 105.674993 | 111.4999854 | 108.5874892 | 0.063772065 |
| homeostatic | 9dpa | 332.8796062 | 359.349949 | 346.1147776 | 0.108655498 |
| homeostatic | 9dpa | 32.38084144 | 28.34977376 | 30.3653076 | -0.191323389 |
| homeostatic | 9dpa | 53.54699983 | 59.25969716 | 56.4033485 | 0.139861708 |
| homeostatic | 9dpa | 23.81506621 | 44.11844367 | 33.96675494 | 0.888832883 |
| homeostatic | 9dpa | 10.34877387 | 22.98639297 | 16.66758342 | 1.151340675 |
| homeostatic | 9dpa | 32.27945886 | 36.18313602 | 34.23129744 | 0.149259697 |
| homeostatic | 9dpa | 580.1364622 | 562.9196281 | 571.5280451 | -0.044317729 |
| homeostatic | 9dpa | 15.02354008 | 39.35238021 | 27.18796014 | 1.389341733 |
| homeostatic | 9dpa | 112.5715609 | 106.6268369 | 109.5991989 | -0.080779097 |
| homeostatic | 9dpa | 331.5508362 | 353.3825826 | 342.4667094 | 0.091306115 |
| homeostatic | 9dpa | 518.0704151 | 539.9724076 | 529.0214114 | 0.061036182 |
| homeostatic | 9dpa | 146.6660017 | 154.5727405 | 150.6193711 | 0.070835181 |
| homeostatic | 9dpa | 522.6223845 | 544.6212909 | 533.6218377 | 0.059549689 |
| homeostatic | 9dpa | 167.27313 | 210.2637311 | 188.7684305 | 0.330426616 |
| homeostatic | 9dpa | 55.05693541 | 60.45420059 | 57.755568 | 0.131460964 |
| homeostatic | 9dpa | 96.04044351 | 107.2192177 | 101.6298306 | 0.155850599 |
| homeostatic | 9dpa | 31.32458768 | 22.08548104 | 26.70503436 | -0.502717016 |
| homeostatic | 9dpa | 29.5471938 | 23.05680358 | 26.30199869 | -0.348707337 |
| homeostatic | 9dpa | 28.5074965 | 10.85282845 | 19.68016248 | -1.389168744 |
| homeostatic | 9dpa | 33.84833396 | 47.5973873 | 40.72286063 | 0.490463056 |
| homeostatic | 9dpa | 104.366104 | 127.7733384 | 116.0697212 | 0.288327074 |
| homeostatic | 9dpa | 29.39963907 | 20.46513579 | 24.93238743 | -0.530982937 |
| homeostatic | 9dpa | 43.97138042 | 23.99092795 | 33.98115418 | -0.87332983 |
| homeostatic | 9dpa | 381.2376257 | 362.302881 | 371.7702533 | -0.071425952 |
| homeostatic | 9dpa | 92.33417907 | 74.98877687 | 83.66147797 | -0.301956771 |
| homeostatic | 9dpa | 12.47189982 | 32.64058931 | 22.55624456 | 1.388048176 |
| homeostatic | 9dpa | 629.442694 | 653.4745877 | 641.4586409 | 0.053416057 |
| homeostatic | 9dpa | 11621.41445 | 12123.821 | 11872.61773 | 0.060986327 |
| homeostatic | 9dpa | 222.4240476 | 238.5388986 | 230.4814731 | 0.097725453 |
| homeostatic | 9dpa | 556.1389894 | 506.3815741 | 531.2602817 | -0.135930639 |
| homeostatic | 9dpa | 95.61896841 | 86.87324786 | 91.24610813 | -0.131826899 |
| homeostatic | 9dpa | 224.5459972 | 218.7343044 | 221.6401508 | -0.040614877 |
| homeostatic | 9dpa | 39.25149259 | 36.01073883 | 37.63111571 | -0.133406497 |
| homeostatic | 9dpa | 8.117970295 | 18.72904746 | 13.42350888 | 1.201130119 |
| homeostatic | 9dpa | 21.55046147 | 29.49992896 | 25.52519522 | 0.453738654 |
| homeostatic | 9dpa | 66.86526598 | 94.46220981 | 80.66373789 | 0.499032706 |
| homeostatic | 9dpa | 287.7288053 | 302.1083771 | 294.9185912 | 0.069655585 |
| homeostatic | 9dpa | 67.99729027 | 71.63402274 | 69.81565651 | 0.080523257 |
| homeostatic | 9dpa | 71.22904317 | 59.88722255 | 65.55813286 | -0.250545193 |
| homeostatic | 9dpa | 104.3739077 | 118.8444242 | 111.609166 | 0.189434629 |

| | | | | | |
|---|---|---|---|---|---|
| homeostatic | 9dpa | 18.87026416 | 9.350129126 | 14.11019664 | -1.004788839 |
| homeostatic | 9dpa | 19.47495936 | 50.85785873 | 35.16640904 | 1.384926289 |
| homeostatic | 9dpa | 710.2737569 | 726.6823273 | 718.4780421 | 0.037445895 |
| homeostatic | 9dpa | 1028.465091 | 943.6339896 | 986.0495404 | -0.122796146 |
| homeostatic | 9dpa | 2281.991396 | 1718.23941 | 2000.115403 | -0.409268726 |
| homeostatic | 9dpa | 127.606963 | 108.3435822 | 117.9752726 | -0.232676089 |
| homeostatic | 9dpa | 112.7725545 | 123.9175507 | 118.3450526 | 0.13543259 |
| homeostatic | 9dpa | 453.5680847 | 429.9193082 | 441.7436964 | -0.079123427 |
| homeostatic | 9dpa | 248.1844876 | 95.20652827 | 171.695508 | -1.382017923 |
| homeostatic | 9dpa | 33.21885736 | 30.80705936 | 32.01295836 | -0.121711667 |
| homeostatic | 9dpa | 219.4216265 | 178.1382113 | 198.7799189 | -0.29964448 |
| homeostatic | 9dpa | 43.5032241 | 55.12233302 | 49.31277856 | 0.336717518 |
| homeostatic | 9dpa | 38.2287442 | 14.66871399 | 26.4487291 | -1.384628265 |
| homeostatic | 9dpa | 15.57293246 | 35.06849551 | 25.32071399 | 1.172395483 |
| homeostatic | 9dpa | 56.39692406 | 48.87006677 | 52.63349542 | -0.196472378 |
| homeostatic | 9dpa | 63.51912416 | 92.62327858 | 78.07120137 | 0.541712997 |
| homeostatic | 9dpa | 34.34031928 | 25.97830163 | 30.15931045 | -0.397535747 |
| homeostatic | 9dpa | 89.73858793 | 82.18278083 | 85.96068438 | -0.123391287 |
| homeostatic | 9dpa | 1008.502552 | 1038.978809 | 1023.740681 | 0.041896427 |
| homeostatic | 9dpa | 15.72518545 | 35.02551947 | 25.37535246 | 1.156494283 |
| homeostatic | 9dpa | 100.5206535 | 113.8567131 | 107.1886833 | 0.177963278 |
| homeostatic | 9dpa | 54.26288108 | 75.62110435 | 64.94199272 | 0.479127263 |
| homeostatic | 9dpa | 215.9178017 | 224.5490662 | 220.233434 | 0.053617186 |
| homeostatic | 9dpa | 26.79036366 | 15.32808625 | 21.05922496 | -0.801660659 |
| homeostatic | 9dpa | 70.1520933 | 111.8284348 | 90.99026407 | 0.672034027 |
| homeostatic | 9dpa | 35.20565085 | 38.74373153 | 36.97469119 | 0.136783652 |
| homeostatic | 9dpa | 12.17695544 | 31.80047319 | 21.98871432 | 1.38291892 |
| homeostatic | 9dpa | 62.60304429 | 67.94164491 | 65.2723446 | 0.11973768 |
| homeostatic | 9dpa | 4598.503866 | 4719.238653 | 4658.871259 | 0.037243836 |
| homeostatic | 9dpa | 46.80169087 | 25.68074865 | 36.24121976 | -0.864986944 |
| homeostatic | 9dpa | 107.1366051 | 124.5100897 | 115.8233474 | 0.213840951 |
| homeostatic | 9dpa | 10.2613701 | 22.91308298 | 16.58722654 | 1.160628156 |
| homeostatic | 9dpa | 10.2613701 | 22.91308298 | 16.58722654 | 1.160628156 |
| homeostatic | 9dpa | 23.13750215 | 26.95959502 | 25.04854859 | 0.211511618 |
| homeostatic | 9dpa | 2893.82745 | 2820.130379 | 2856.978915 | -0.037959545 |
| homeostatic | 9dpa | 66.55373965 | 40.9080639 | 53.73090177 | -0.703069499 |
| homeostatic | 9dpa | 60.44330732 | 86.47481183 | 73.45905957 | 0.51496318 |
| homeostatic | 9dpa | 49.40281373 | 55.43665544 | 52.41973459 | 0.156859883 |
| homeostatic | 9dpa | 52.47880026 | 87.81895415 | 70.14887721 | 0.742937119 |
| homeostatic | 9dpa | 108.6453554 | 88.85688475 | 98.75112009 | -0.292632735 |
| homeostatic | 9dpa | 130.2132985 | 112.949339 | 121.5813187 | -0.203670681 |
| homeostatic | 9dpa | 39.42984023 | 17.70928525 | 28.56956274 | -1.156807712 |
| homeostatic | 9dpa | 194.3545897 | 138.6636943 | 166.509142 | -0.486615288 |
| homeostatic | 9dpa | 25.4049074 | 20.74016713 | 23.07253727 | -0.293550655 |
| homeostatic | 9dpa | 31.73211935 | 44.01621367 | 37.87416651 | 0.472109762 |

| | | | | | |
|---|---|---|---|---|---|
| homeostatic | 9dpa | 89.10736762 | 102.1929448 | 95.65015619 | 0.192361635 |
| homeostatic | 9dpa | 292.8557745 | 253.0663391 | 272.9610568 | -0.210481719 |
| homeostatic | 9dpa | 388.5079117 | 379.1647447 | 383.8363282 | -0.039498137 |
| homeostatic | 9dpa | 67.54375857 | 108.4663656 | 88.00506207 | 0.683320725 |
| homeostatic | 9dpa | 67.54375857 | 108.4663656 | 88.00506207 | 0.683320725 |
| homeostatic | 9dpa | 59.7874035 | 36.96395073 | 48.37567711 | -0.695026449 |
| homeostatic | 9dpa | 37.66314659 | 69.4059563 | 53.53455145 | 0.882461563 |
| homeostatic | 9dpa | 43.558087 | 23.62782778 | 33.59295739 | -0.883335481 |
| homeostatic | 9dpa | 29.64260218 | 16.270406 | 22.95650409 | -0.861830617 |
| homeostatic | 9dpa | 23.66900714 | 27.85079127 | 25.7598992 | 0.223451015 |
| homeostatic | 9dpa | 69.77618044 | 61.00540021 | 65.39079032 | -0.200668971 |
| homeostatic | 9dpa | 30.74019678 | 11.81207244 | 21.27613461 | -1.379686999 |
| homeostatic | 9dpa | 207.3553722 | 194.893427 | 201.1243996 | -0.088683209 |
| homeostatic | 9dpa | 178.6460323 | 83.72651797 | 131.1862751 | -1.093444079 |
| homeostatic | 9dpa | 27.6359769 | 39.01866144 | 33.32731917 | 0.497497621 |
| homeostatic | 9dpa | 33.79268612 | 12.99327969 | 23.39298291 | -1.378943929 |
| homeostatic | 9dpa | 134.3774621 | 113.9812624 | 124.1793623 | -0.235497955 |
| homeostatic | 9dpa | 20.9183655 | 8.032209262 | 14.47528738 | -1.380954025 |
| homeostatic | 9dpa | 18.91673751 | 25.39861048 | 22.157674 | 0.415255788 |
| homeostatic | 9dpa | 83.50412384 | 92.28716741 | 87.89564562 | 0.145923615 |
| homeostatic | 9dpa | 93.04967454 | 99.6194409 | 96.33455772 | 0.095922924 |
| homeostatic | 9dpa | 47.95254081 | 37.39101077 | 42.67177579 | -0.3630878 |
| homeostatic | 9dpa | 29.52830533 | 18.78188467 | 24.155095 | -0.653179081 |
| homeostatic | 9dpa | 35.00116703 | 21.81657794 | 28.40887248 | -0.681495794 |
| homeostatic | 9dpa | 23.94644608 | 17.36267856 | 20.65456232 | -0.461245022 |
| homeostatic | 9dpa | 33.56927132 | 36.72921422 | 35.14924277 | 0.143228379 |
| homeostatic | 9dpa | 165.9790187 | 183.9236415 | 174.9513301 | 0.149430247 |
| homeostatic | 9dpa | 98.89975218 | 93.59595892 | 96.24785555 | -0.087937346 |
| homeostatic | 9dpa | 1026.764234 | 981.7011249 | 1004.23268 | -0.065763663 |
| homeostatic | 9dpa | 68.54881437 | 79.25992511 | 73.90436974 | 0.201309322 |
| homeostatic | 9dpa | 4818.597288 | 4496.775623 | 4657.686456 | -0.099497437 |
| homeostatic | 9dpa | 49.7387064 | 22.67917909 | 36.20894275 | -1.132802343 |
| homeostatic | 9dpa | 49.05928773 | 56.99462302 | 53.02695537 | 0.225064174 |
| homeostatic | 9dpa | 30.96982032 | 35.73705822 | 33.35343927 | 0.203848434 |
| homeostatic | 9dpa | 151.2141661 | 141.8366475 | 146.5254068 | -0.092839387 |
| homeostatic | 9dpa | 91.53742079 | 105.1630255 | 98.35022313 | 0.199845733 |
| homeostatic | 9dpa | 46.92138457 | 86.82541232 | 66.87339844 | 0.888203528 |
| homeostatic | 9dpa | 285.1259127 | 301.7636797 | 293.4447962 | 0.084151485 |
| homeostatic | 9dpa | 29.29286424 | 25.09913486 | 27.19599955 | -0.213851102 |
| homeostatic | 9dpa | 48.29926242 | 77.19363531 | 62.74644886 | 0.677791354 |
| homeostatic | 9dpa | 263.6869666 | 228.8997705 | 246.2933686 | -0.206663087 |
| homeostatic | 9dpa | 109.4402663 | 157.6937872 | 133.5670268 | 0.526611614 |
| homeostatic | 9dpa | 48.98905482 | 79.70331421 | 64.34618451 | 0.701675335 |
| homeostatic | 9dpa | 41.75698801 | 26.70942123 | 34.23320462 | -0.643487503 |
| homeostatic | 9dpa | 128.0616228 | 92.10294914 | 110.0822859 | -0.4752071 |

| | | | | | |
|---|---|---|---|---|---|
| homeostatic | 9dpa | 25.35165625 | 11.50775325 | 18.42970475 | -1.137430648 |
| homeostatic | 9dpa | 54.85425715 | 51.50761829 | 53.18093772 | -0.086763867 |
| homeostatic | 9dpa | 774.6975271 | 723.3197495 | 749.0086383 | -0.098830402 |
| homeostatic | 9dpa | 144.0481575 | 103.2139649 | 123.6310612 | -0.481780212 |
| homeostatic | 9dpa | 18.41218681 | 22.54264338 | 20.4774151 | 0.294625549 |
| homeostatic | 9dpa | 71.92583993 | 81.00518198 | 76.46551095 | 0.166986675 |
| homeostatic | 9dpa | 37.25330199 | 33.5167137 | 35.38500784 | -0.145013573 |
| homeostatic | 9dpa | 924.6073452 | 869.7003242 | 897.1538347 | -0.088150133 |
| homeostatic | 9dpa | 56.6006241 | 30.99008828 | 43.79535619 | -0.867482594 |
| homeostatic | 9dpa | 33.37857302 | 35.6395873 | 34.50908016 | 0.10621748 |
| homeostatic | 9dpa | 42.16524966 | 57.30756177 | 49.73640571 | 0.440558704 |
| homeostatic | 9dpa | 2098.979315 | 2027.044312 | 2063.011814 | -0.049624075 |
| homeostatic | 9dpa | 40.5752441 | 74.17653863 | 57.37589137 | 0.870475008 |
| homeostatic | 9dpa | 53.05064937 | 24.14225844 | 38.5964539 | -1.137860367 |
| homeostatic | 9dpa | 248.8756339 | 204.0169237 | 226.4462788 | -0.287349504 |
| homeostatic | 9dpa | 86.26172755 | 102.9487347 | 94.60523112 | 0.257774228 |
| homeostatic | 9dpa | 36.56493241 | 28.93069485 | 32.74781363 | -0.333934197 |
| homeostatic | 9dpa | 76.07860944 | 88.38826779 | 82.23343862 | 0.210800332 |
| homeostatic | 9dpa | 394.1379134 | 425.6539179 | 409.8959156 | 0.112543392 |
| homeostatic | 9dpa | 34949.43758 | 37356.89637 | 36153.16697 | 0.096095199 |
| homeostatic | 9dpa | 102.9176484 | 110.6225249 | 106.7700866 | 0.108712829 |
| homeostatic | 9dpa | 55.50198534 | 47.67687266 | 51.589429 | -0.230088339 |
| homeostatic | 9dpa | 55.55744134 | 25.44709441 | 40.50226787 | -1.125781003 |
| homeostatic | 9dpa | 27.79641111 | 12.52249437 | 20.15945274 | -1.146193939 |
| homeostatic | 9dpa | 108.1053493 | 125.4849641 | 116.7951567 | 0.214535216 |
| homeostatic | 9dpa | 25.74967503 | 11.68766141 | 18.71866822 | -1.134315229 |
| homeostatic | 9dpa | 143.0533278 | 201.5796849 | 172.3165063 | 0.494734479 |
| homeostatic | 9dpa | 26.48443122 | 34.47080769 | 30.47761945 | 0.379207825 |
| homeostatic | 9dpa | 33.01824187 | 38.79322505 | 35.90573346 | 0.225802377 |
| homeostatic | 9dpa | 33.96304139 | 20.54927839 | 27.25615989 | -0.72260627 |
| homeostatic | 9dpa | 112.285661 | 79.57433748 | 95.92999926 | -0.495630695 |
| homeostatic | 9dpa | 99.29062631 | 88.22985342 | 93.76023987 | -0.175544002 |
| homeostatic | 9dpa | 58.99002949 | 26.99577383 | 42.99290166 | -1.128083331 |
| homeostatic | 9dpa | 24.76325319 | 29.0731841 | 26.91821865 | 0.224162356 |
| homeostatic | 9dpa | 23.57133971 | 15.66286111 | 19.61710041 | -0.588907029 |
| homeostatic | 9dpa | 6364.429079 | 6545.149368 | 6454.789223 | 0.04054404 |
| homeostatic | 9dpa | 36.32692849 | 40.85257011 | 38.5897493 | 0.165166939 |
| homeostatic | 9dpa | 23.05073526 | 13.967359 | 18.50904713 | -0.723289447 |
| homeostatic | 9dpa | 23.05073526 | 13.967359 | 18.50904713 | -0.723289447 |
| homeostatic | 9dpa | 23.05073526 | 13.967359 | 18.50904713 | -0.723289447 |
| homeostatic | 9dpa | 20.52299758 | 24.58104096 | 22.55201927 | 0.243083723 |
| homeostatic | 9dpa | 43.71249903 | 36.26259662 | 39.98754782 | -0.267296763 |
| homeostatic | 9dpa | 137.3543147 | 151.4761292 | 144.415222 | 0.137946151 |
| homeostatic | 9dpa | 25.66592446 | 9.922140854 | 17.79403266 | -1.371125571 |
| homeostatic | 9dpa | 51.39546415 | 59.35131355 | 55.37338885 | 0.200548816 |

| | | | | | |
|---|---|---|---|---|---|
| homeostatic | 9dpa | 62.96085029 | 40.17214962 | 51.56649995 | -0.647118026 |
| homeostatic | 9dpa | 51.56025126 | 32.13691986 | 41.84858556 | -0.682947401 |
| homeostatic | 9dpa | 268.9214487 | 300.1063347 | 284.5138917 | 0.157670564 |
| homeostatic | 9dpa | 117.8112015 | 83.77739026 | 100.7942959 | -0.490443042 |
| homeostatic | 9dpa | 8.054768632 | 20.83199923 | 14.44338393 | 1.371016309 |
| homeostatic | 9dpa | 34.98694661 | 39.71976237 | 37.35335449 | 0.178797324 |
| homeostatic | 9dpa | 38.55404889 | 43.39860525 | 40.97632707 | 0.168330937 |
| homeostatic | 9dpa | 9.696464519 | 21.40978728 | 15.5531259 | 1.140190649 |
| homeostatic | 9dpa | 95.15633615 | 89.43656879 | 92.29645247 | -0.086055588 |
| homeostatic | 9dpa | 139.4610958 | 130.4958443 | 134.97847 | -0.092387404 |
| homeostatic | 9dpa | 42.68566107 | 35.19015816 | 38.93790962 | -0.267724844 |
| homeostatic | 9dpa | 15.02354008 | 38.74728051 | 26.88541029 | 1.367487532 |
| homeostatic | 9dpa | 1682.635116 | 1507.395687 | 1595.015401 | -0.158588183 |
| homeostatic | 9dpa | 22.06167859 | 30.98244933 | 26.52206396 | 0.488990739 |
| homeostatic | 9dpa | 2098.423428 | 2242.135693 | 2170.279561 | 0.095997046 |
| homeostatic | 9dpa | 44.4420234 | 52.90367644 | 48.67284992 | 0.246112392 |
| homeostatic | 9dpa | 27.08829647 | 14.6674631 | 20.87787979 | -0.884318196 |
| homeostatic | 9dpa | 29.48513744 | 23.03162007 | 26.25837876 | -0.360210251 |
| homeostatic | 9dpa | 320.277017 | 339.7635791 | 330.020298 | 0.086815247 |
| homeostatic | 9dpa | 211.275859 | 218.4408341 | 214.8583465 | 0.042186307 |
| homeostatic | 9dpa | 111.9664274 | 126.4895486 | 119.227988 | 0.172359298 |
| homeostatic | 9dpa | 39.14877891 | 46.0866894 | 42.61773416 | 0.242934702 |
| homeostatic | 9dpa | 934.3180352 | 1019.085702 | 976.7018685 | 0.124444117 |
| homeostatic | 9dpa | 53.57594159 | 49.3512623 | 51.46360195 | -0.110213191 |
| homeostatic | 9dpa | 294.0380964 | 280.8945635 | 287.4663299 | -0.069120642 |
| homeostatic | 9dpa | 145.0623097 | 128.3839521 | 136.7231309 | -0.173004621 |
| homeostatic | 9dpa | 41.67079977 | 44.37936351 | 43.02508164 | 0.089919818 |
| homeostatic | 9dpa | 142.2218227 | 148.0170928 | 145.1194577 | 0.054283888 |
| homeostatic | 9dpa | 76.66891102 | 89.82312335 | 83.24601718 | 0.228307286 |
| homeostatic | 9dpa | 9.459265974 | 20.75988751 | 15.10957674 | 1.136093321 |
| homeostatic | 9dpa | 152.5145073 | 271.4024549 | 211.9584811 | 0.831505718 |
| homeostatic | 9dpa | 49.46119803 | 36.58582846 | 43.02351325 | -0.431949021 |
| homeostatic | 9dpa | 161.9358207 | 234.1816982 | 198.0587594 | 0.532148172 |
| homeostatic | 9dpa | 24.78983129 | 32.13566827 | 28.46274978 | 0.376037214 |
| homeostatic | 9dpa | 15.27074223 | 33.45534521 | 24.36304372 | 1.1296898 |
| homeostatic | 9dpa | 17.19472827 | 44.22954916 | 30.71213872 | 1.363098313 |
| homeostatic | 9dpa | 24.75802991 | 13.19306874 | 18.97554933 | -0.908829823 |
| homeostatic | 9dpa | 399.8484405 | 415.3759865 | 407.6122135 | 0.054296881 |
| homeostatic | 9dpa | 68.26360567 | 71.52844306 | 69.89602437 | 0.07320895 |
| homeostatic | 9dpa | 112.0852848 | 129.9101545 | 120.9977196 | 0.212546692 |
| homeostatic | 9dpa | 363.8103444 | 397.0033648 | 380.4068546 | 0.125767471 |
| homeostatic | 9dpa | 44.37779094 | 51.03643605 | 47.7071135 | 0.212391167 |
| homeostatic | 9dpa | 35.87360038 | 29.59438986 | 32.73399512 | -0.286040089 |
| homeostatic | 9dpa | 418.307998 | 390.5186391 | 404.4133185 | -0.098989828 |
| homeostatic | 9dpa | 828.263841 | 801.5014388 | 814.8826399 | -0.046701508 |

| | | | | | |
|---|---|---|---|---|---|
| homeostatic | 9dpa | 51.09872175 | 42.83089986 | 46.9648108 | -0.260653507 |
| homeostatic | 9dpa | 32.77804059 | 28.13942435 | 30.45873247 | -0.227891347 |
| homeostatic | 9dpa | 284.1271816 | 204.1396534 | 244.1334175 | -0.476524926 |
| homeostatic | 9dpa | 24.67732517 | 44.82626133 | 34.75179325 | 0.862525349 |
| homeostatic | 9dpa | 208.7937535 | 200.8894784 | 204.841616 | -0.056348936 |
| homeostatic | 9dpa | 47.80446718 | 52.2022509 | 50.00335904 | 0.130467776 |
| homeostatic | 9dpa | 61.81434619 | 54.75158265 | 58.28296442 | -0.186242638 |
| homeostatic | 9dpa | 97.69654857 | 250.5523754 | 174.124462 | 1.358736714 |
| homeostatic | 9dpa | 89.21524661 | 94.61544794 | 91.91534728 | 0.092216536 |
| homeostatic | 9dpa | 69.15760437 | 76.93939402 | 73.0484992 | 0.145411537 |
| homeostatic | 9dpa | 23.18820118 | 32.74934157 | 27.96877137 | 0.49928267 |
| homeostatic | 9dpa | 26.65487362 | 10.39033907 | 18.52260635 | -1.362367278 |
| homeostatic | 9dpa | 40.44944616 | 43.29452498 | 41.87198557 | 0.104853227 |
| homeostatic | 9dpa | 31.40576945 | 26.53761578 | 28.97169261 | -0.254830095 |
| homeostatic | 9dpa | 131.7325025 | 90.95124548 | 111.341874 | -0.533574322 |
| homeostatic | 9dpa | 167.9268608 | 184.2217147 | 176.0742878 | 0.128965074 |
| homeostatic | 9dpa | 49.67455876 | 36.05850264 | 42.8665307 | -0.459002746 |
| homeostatic | 9dpa | 75.41281942 | 53.90821836 | 64.66051889 | -0.485082938 |
| homeostatic | 9dpa | 22.40426416 | 26.01223936 | 24.20825176 | 0.204428852 |
| homeostatic | 9dpa | 72.77447573 | 81.88438411 | 77.32942992 | 0.16776612 |
| homeostatic | 9dpa | 52.57914279 | 46.80409101 | 49.6916169 | -0.160295693 |
| homeostatic | 9dpa | 108.1921423 | 115.9788875 | 112.0855149 | 0.103287112 |
| homeostatic | 9dpa | 181.8112309 | 171.1170707 | 176.4641508 | -0.089906923 |
| homeostatic | 9dpa | 115.0201905 | 70.71820952 | 92.8692 | -0.701584292 |
| homeostatic | 9dpa | 51.65618201 | 32.18250315 | 41.91934258 | -0.684576248 |
| homeostatic | 9dpa | 17.27473372 | 21.46704101 | 19.37088737 | 0.308334087 |
| homeostatic | 9dpa | 29.06739133 | 46.29762119 | 37.68250626 | 0.66950834 |
| homeostatic | 9dpa | 70.17711801 | 44.13261877 | 57.15486839 | -0.667413234 |
| homeostatic | 9dpa | 46.46625589 | 42.33526758 | 44.40076174 | -0.146922284 |
| homeostatic | 9dpa | 753.5689504 | 799.5757204 | 776.5723354 | 0.084656527 |
| homeostatic | 9dpa | 111.8742545 | 91.51671747 | 101.695486 | -0.28486733 |
| homeostatic | 9dpa | 4716.567682 | 4808.41315 | 4762.490416 | 0.027487342 |
| homeostatic | 9dpa | 900.7983383 | 960.2904612 | 930.5443998 | 0.093461141 |
| homeostatic | 9dpa | 102.9501306 | 76.12010513 | 89.53511789 | -0.436315734 |
| homeostatic | 9dpa | 2645.145368 | 2547.984264 | 2596.564816 | -0.054515874 |
| homeostatic | 9dpa | 300.6735896 | 291.6636712 | 296.1686304 | -0.050163 |
| homeostatic | 9dpa | 24.03778166 | 13.14680946 | 18.59229556 | -0.873212216 |
| homeostatic | 9dpa | 33.8917367 | 15.6948596 | 24.79329815 | -1.106884556 |
| homeostatic | 9dpa | 41.80229898 | 33.83628455 | 37.81929176 | -0.300155071 |
| homeostatic | 9dpa | 20.54884619 | 12.9639197 | 16.75638294 | -0.660493201 |
| homeostatic | 9dpa | 172.8459337 | 185.5822834 | 179.2141085 | 0.099601765 |
| homeostatic | 9dpa | 326.6615955 | 289.4652257 | 308.0634106 | -0.172186785 |
| homeostatic | 9dpa | 699.0029278 | 647.3101094 | 673.1565186 | -0.112698993 |
| homeostatic | 9dpa | 36.38106055 | 50.94317115 | 43.66211585 | 0.487031396 |
| homeostatic | 9dpa | 61.20950047 | 45.36339192 | 53.28644619 | -0.430304977 |

| | | | | | |
|---|---|---|---|---|---|
| homeostatic | 9dpa | 36.37637447 | 14.18155627 | 25.27896537 | -1.357700456 |
| homeostatic | 9dpa | 26.19012808 | 10.18496208 | 18.18754508 | -1.358953304 |
| homeostatic | 9dpa | 197.4010982 | 152.8372053 | 175.1191518 | -0.371117599 |
| homeostatic | 9dpa | 181.6653859 | 112.9868193 | 147.3261026 | -0.68536132 |
| homeostatic | 9dpa | 122.8097506 | 100.2702815 | 111.540016 | -0.29299213 |
| homeostatic | 9dpa | 70.43381728 | 85.36645938 | 77.90013833 | 0.275106347 |
| homeostatic | 9dpa | 19.58362204 | 28.14789003 | 23.86575603 | 0.519133464 |
| homeostatic | 9dpa | 133.1766985 | 150.2021374 | 141.689418 | 0.171821391 |
| homeostatic | 9dpa | 40.92778883 | 30.24083033 | 35.58430958 | -0.441080473 |
| homeostatic | 9dpa | 63.04005047 | 34.46966777 | 48.75485912 | -0.872308777 |
| homeostatic | 9dpa | 273.0598893 | 238.1444493 | 255.6021693 | -0.19932487 |
| homeostatic | 9dpa | 294.2285927 | 334.0098071 | 314.1191999 | 0.183600825 |
| homeostatic | 9dpa | 46.85184451 | 37.04695522 | 41.94939987 | -0.340159479 |
| homeostatic | 9dpa | 127.7690851 | 69.02451907 | 98.3968021 | -0.888260881 |
| homeostatic | 9dpa | 70.56116999 | 62.7503982 | 66.65578409 | -0.164727985 |
| homeostatic | 9dpa | 87.91141378 | 92.77895011 | 90.34518195 | 0.0754319 |
| homeostatic | 9dpa | 11.10511578 | 20.74451435 | 15.92481507 | 0.900292724 |
| homeostatic | 9dpa | 106.0907493 | 95.19107823 | 100.6409138 | -0.162646637 |
| homeostatic | 9dpa | 200.9089254 | 144.9521363 | 172.9305308 | -0.470528634 |
| homeostatic | 9dpa | 386.4283908 | 401.4261033 | 393.927247 | 0.054997688 |
| homeostatic | 9dpa | 10.2613701 | 26.29213958 | 18.27675484 | 1.357415392 |
| homeostatic | 9dpa | 65.30477738 | 53.71028309 | 59.50753024 | -0.279997958 |
| homeostatic | 9dpa | 51.06759817 | 23.39497278 | 37.23128548 | -1.125226897 |
| homeostatic | 9dpa | 37.2803198 | 30.5391835 | 33.90975165 | -0.296250716 |
| homeostatic | 9dpa | 27.8894262 | 43.8034075 | 35.84641685 | 0.651443 |
| homeostatic | 9dpa | 114.2023324 | 100.7532125 | 107.4777724 | -0.17680617 |
| homeostatic | 9dpa | 101.7469175 | 95.15603206 | 98.45147477 | -0.09408024 |
| homeostatic | 9dpa | 23.15664319 | 19.22545928 | 21.19105123 | -0.270754732 |
| homeostatic | 9dpa | 40.05797348 | 55.22568705 | 47.64183026 | 0.461354962 |
| homeostatic | 9dpa | 34.12040386 | 31.95371738 | 33.03706062 | -0.104824423 |
| homeostatic | 9dpa | 9.470965344 | 24.27111506 | 16.8710402 | 1.356348711 |
| homeostatic | 9dpa | 1589.005758 | 1626.577593 | 1607.791675 | 0.034930067 |
| homeostatic | 9dpa | 22.64049579 | 28.78130348 | 25.71089964 | 0.338282866 |
| homeostatic | 9dpa | 65.41321318 | 46.85898018 | 56.13609668 | -0.48184405 |
| homeostatic | 9dpa | 1212.567901 | 1067.087472 | 1139.827686 | -0.18483913 |
| homeostatic | 9dpa | 29.89423208 | 40.7612406 | 35.32773634 | 0.449602121 |
| homeostatic | 9dpa | 55.68841568 | 45.98189014 | 50.83515291 | -0.283406089 |
| homeostatic | 9dpa | 168.1748056 | 182.2035704 | 175.189188 | 0.11048674 |
| homeostatic | 9dpa | 81.93931157 | 91.30585601 | 86.62258379 | 0.158244076 |
| homeostatic | 9dpa | 13.58925179 | 24.69222268 | 19.14073724 | 0.860729358 |
| homeostatic | 9dpa | 25.51980433 | 29.41725507 | 27.4685297 | 0.212351901 |
| homeostatic | 9dpa | 19.84392739 | 50.7055826 | 35.27475499 | 1.352945335 |
| homeostatic | 9dpa | 127.1628195 | 135.6212324 | 131.3920259 | 0.086782787 |
| homeostatic | 9dpa | 9.019966995 | 23.10234892 | 16.06115796 | 1.355426591 |
| homeostatic | 9dpa | 130.432513 | 124.7561343 | 127.5943236 | -0.060601255 |

| | | | | | |
|---|---|---|---|---|---|
| homeostatic | 9dpa | 52.43987389 | 61.1711698 | 56.80552184 | 0.214119883 |
| homeostatic | 9dpa | 283.3144357 | 295.9461137 | 289.6302747 | 0.063830827 |
| homeostatic | 9dpa | 36.44599537 | 78.43348285 | 57.43973911 | 1.106263685 |
| homeostatic | 9dpa | 44.21864387 | 46.88949285 | 45.55406836 | 0.101583928 |
| homeostatic | 9dpa | 28.28836245 | 52.41216175 | 40.3502621 | 0.890367961 |
| homeostatic | 9dpa | 204.8320905 | 183.7027101 | 194.2674003 | -0.156108812 |
| homeostatic | 9dpa | 38.40374288 | 41.55027299 | 39.97700793 | 0.118653225 |
| homeostatic | 9dpa | 181.4011019 | 191.7793315 | 186.5902167 | 0.081376111 |
| homeostatic | 9dpa | 98.82768981 | 103.1392029 | 100.9834463 | 0.062332934 |
| homeostatic | 9dpa | 40.67985789 | 29.35420818 | 35.01703304 | -0.476407684 |
| homeostatic | 9dpa | 77.73530633 | 49.16155883 | 63.44843258 | -0.659965432 |
| homeostatic | 9dpa | 62.85365499 | 70.12653574 | 66.49009536 | 0.159141119 |
| homeostatic | 9dpa | 63206.57237 | 67161.02119 | 65183.79678 | 0.087562499 |
| homeostatic | 9dpa | 16.1363949 | 41.1623977 | 28.6493963 | 1.351581207 |
| homeostatic | 9dpa | 63.54697668 | 59.78257732 | 61.664777 | -0.081604821 |
| homeostatic | 9dpa | 633.8706666 | 650.8898052 | 642.3802359 | 0.035002704 |
| homeostatic | 9dpa | 69.52640756 | 62.73315005 | 66.12977881 | -0.149072744 |
| homeostatic | 9dpa | 48.52359556 | 88.28797836 | 68.40578696 | 0.863389246 |
| homeostatic | 9dpa | 31.6987273 | 20.39893191 | 26.0488296 | -0.634308518 |
| homeostatic | 9dpa | 131.2997844 | 71.28327786 | 101.2915312 | -0.880366979 |
| homeostatic | 9dpa | 131.2997844 | 71.28327786 | 101.2915312 | -0.880366979 |
| homeostatic | 9dpa | 22.39837203 | 17.21993684 | 19.80915443 | -0.380279166 |
| homeostatic | 9dpa | 32.51713821 | 59.08863406 | 45.80288614 | 0.861254306 |
| homeostatic | 9dpa | 670.5360472 | 625.7772064 | 648.1566268 | -0.101607581 |
| homeostatic | 9dpa | 2217.815945 | 2157.405893 | 2187.610919 | -0.03838281 |
| homeostatic | 9dpa | 62.22138974 | 28.64946397 | 45.43542686 | -1.119085064 |
| homeostatic | 9dpa | 1348.934266 | 1303.570387 | 1326.252327 | -0.048842412 |
| homeostatic | 9dpa | 19.85758639 | 25.39741378 | 22.62750008 | 0.339165985 |
| homeostatic | 9dpa | 71.12370253 | 39.08092595 | 55.10231424 | -0.862385832 |
| homeostatic | 9dpa | 44.91333564 | 35.85076109 | 40.38204836 | -0.326024842 |
| homeostatic | 9dpa | 18.7053729 | 34.12487504 | 26.41512397 | 0.86815307 |
| homeostatic | 9dpa | 140.6493371 | 167.0613878 | 153.8553624 | 0.248162452 |
| homeostatic | 9dpa | 65.10318444 | 87.03447568 | 76.06883006 | 0.419136108 |
| homeostatic | 9dpa | 13.72373471 | 21.18221461 | 17.45297466 | 0.615030775 |
| homeostatic | 9dpa | 29.60960404 | 25.55206983 | 27.58083693 | -0.213499134 |
| homeostatic | 9dpa | 46.68071512 | 51.0598542 | 48.87028466 | 0.135924984 |
| homeostatic | 9dpa | 771.550202 | 726.8076123 | 749.1789072 | -0.086011181 |
| homeostatic | 9dpa | 21.92909672 | 26.42799529 | 24.17854601 | 0.24950483 |
| homeostatic | 9dpa | 27.07693085 | 22.35059896 | 24.7137649 | -0.272793506 |
| homeostatic | 9dpa | 33.87267862 | 29.67055938 | 31.771619 | -0.209295477 |
| homeostatic | 9dpa | 87.70928734 | 63.38889538 | 75.54909136 | -0.466944419 |
| homeostatic | 9dpa | 92.51330805 | 101.2232238 | 96.86826591 | 0.129309901 |
| homeostatic | 9dpa | 28.74958788 | 24.34115593 | 26.54537191 | -0.25499741 |
| homeostatic | 9dpa | 24.13209048 | 37.43180833 | 30.7819494 | 0.634965902 |
| homeostatic | 9dpa | 129.2052691 | 109.0615898 | 119.1334294 | -0.242583809 |

| | | | | | |
|---|---|---|---|---|---|
| homeostatic | 9dpa | 20.22236123 | 36.41731803 | 28.31983963 | 0.848737403 |
| homeostatic | 9dpa | 18.95211221 | 24.84617698 | 21.8991446 | 0.401528563 |
| homeostatic | 9dpa | 68.24880436 | 42.32765493 | 55.28822965 | -0.689737842 |
| homeostatic | 9dpa | 550.127038 | 535.8769406 | 543.0019893 | -0.039459704 |
| homeostatic | 9dpa | 95.80983961 | 83.62897037 | 89.71940499 | -0.194971795 |
| homeostatic | 9dpa | 605.6718738 | 530.9228917 | 568.2973828 | -0.190770811 |
| homeostatic | 9dpa | 242.8770988 | 305.0962493 | 273.9866741 | 0.32789314 |
| homeostatic | 9dpa | 35.07989566 | 47.22079841 | 41.15034704 | 0.428675645 |
| homeostatic | 9dpa | 115.6201022 | 130.4322037 | 123.026153 | 0.17512917 |
| homeostatic | 9dpa | 152.0247364 | 140.2604543 | 146.1425953 | -0.116033923 |
| homeostatic | 9dpa | 2204.181155 | 2260.582923 | 2232.382039 | 0.036532177 |
| homeostatic | 9dpa | 50.5047955 | 23.34943967 | 36.92711759 | -1.111908519 |
| homeostatic | 9dpa | 29.57662015 | 34.15910107 | 31.86786061 | 0.199310523 |
| homeostatic | 9dpa | 650.4481151 | 619.7421832 | 635.0951492 | -0.069917998 |
| homeostatic | 9dpa | 18.89025832 | 29.94272528 | 24.4164918 | 0.662726462 |
| homeostatic | 9dpa | 174.4460716 | 167.5219541 | 170.9840129 | -0.048605465 |
| homeostatic | 9dpa | 52.78192785 | 24.21015577 | 38.49604181 | -1.12176446 |
| homeostatic | 9dpa | 39.87902135 | 34.35510439 | 37.11706287 | -0.209814731 |
| homeostatic | 9dpa | 5100.025201 | 5349.110689 | 5224.567945 | 0.069037955 |
| homeostatic | 9dpa | 157.8331604 | 176.6691672 | 167.2511638 | 0.16406116 |
| homeostatic | 9dpa | 44.86388235 | 60.7690163 | 52.81644933 | 0.436588612 |
| homeostatic | 9dpa | 18.58456571 | 33.36149339 | 25.97302955 | 0.842537425 |
| homeostatic | 9dpa | 59.41820116 | 66.45600262 | 62.93710189 | 0.163754493 |
| homeostatic | 9dpa | 55.41986089 | 87.03266305 | 71.22626197 | 0.651212715 |
| homeostatic | 9dpa | 1293.845859 | 1333.161984 | 1313.503921 | 0.042336826 |
| homeostatic | 9dpa | 16.97103601 | 43.14200857 | 30.05652229 | 1.346520757 |
| homeostatic | 9dpa | 108.5719239 | 113.3301266 | 110.9510252 | 0.064502215 |
| homeostatic | 9dpa | 57.42964079 | 49.29319396 | 53.36141737 | -0.218061179 |
| homeostatic | 9dpa | 125.9631026 | 112.7692325 | 119.3661675 | -0.156331152 |
| homeostatic | 9dpa | 29.73935538 | 47.28270115 | 38.51102826 | 0.669548669 |
| homeostatic | 9dpa | 130.9057223 | 118.4947041 | 124.7002132 | -0.144540306 |
| homeostatic | 9dpa | 57.50590477 | 26.71465465 | 42.11027971 | -1.103608485 |
| homeostatic | 9dpa | 84.77267944 | 52.86471496 | 68.8186972 | -0.680070918 |
| homeostatic | 9dpa | 73.9356572 | 78.30524333 | 76.12045026 | 0.090460928 |
| homeostatic | 9dpa | 81.68786378 | 50.96685564 | 66.32735971 | -0.678105811 |
| homeostatic | 9dpa | 63.62688605 | 58.77157657 | 61.19923131 | -0.12891156 |
| homeostatic | 9dpa | 21.2485503 | 26.23516367 | 23.74185699 | 0.295345301 |
| homeostatic | 9dpa | 24.44475465 | 32.49911477 | 28.47193471 | 0.414260895 |
| homeostatic | 9dpa | 35.87106492 | 16.69665915 | 26.28386204 | -1.099690379 |
| homeostatic | 9dpa | 311.1273772 | 299.8949916 | 305.5111844 | -0.055220144 |
| homeostatic | 9dpa | 27.67549352 | 10.85282845 | 19.26416099 | -1.346433399 |
| homeostatic | 9dpa | 42.98193461 | 27.46503535 | 35.22348498 | -0.646482117 |
| homeostatic | 9dpa | 76.65910488 | 97.05177706 | 86.85544097 | 0.3386441 |
| homeostatic | 9dpa | 24.48806871 | 44.57484653 | 34.53145762 | 0.865096983 |
| homeostatic | 9dpa | 43.68926818 | 68.65847054 | 56.17386936 | 0.652101077 |

| | | | | | |
|---|---|---|---|---|---|
| homeostatic | 9dpa | 102.7531825 | 166.459463 | 134.6063227 | 0.695616172 |
| homeostatic | 9dpa | 128.9073135 | 139.9512017 | 134.4292576 | 0.118298605 |
| homeostatic | 9dpa | 523.0688329 | 546.0579546 | 534.5633938 | 0.063195541 |
| homeostatic | 9dpa | 29.77653658 | 24.21004488 | 26.99329073 | -0.292147577 |
| homeostatic | 9dpa | 33.75976434 | 31.24261758 | 32.50119096 | -0.131007558 |
| homeostatic | 9dpa | 72.80174699 | 79.87088204 | 76.33631452 | 0.1383879 |
| homeostatic | 9dpa | 221.0407714 | 201.5827944 | 211.3117829 | -0.132907422 |
| homeostatic | 9dpa | 31.35906786 | 25.16777939 | 28.26342362 | -0.317590757 |
| homeostatic | 9dpa | 29.53491076 | 40.9511796 | 35.24304518 | 0.469494974 |
| homeostatic | 9dpa | 22.59638747 | 15.23152121 | 18.91395434 | -0.575398925 |
| homeostatic | 9dpa | 972.3508595 | 999.8835345 | 986.117197 | 0.039805429 |
| homeostatic | 9dpa | 39.03975274 | 18.14789649 | 28.59382462 | -1.103607173 |
| homeostatic | 9dpa | 178.4869311 | 154.9736294 | 166.7302802 | -0.206092781 |
| homeostatic | 9dpa | 45.79425505 | 49.46706097 | 47.63065801 | 0.112534664 |
| homeostatic | 9dpa | 146.080102 | 116.6171584 | 131.3486302 | -0.325223488 |
| homeostatic | 9dpa | 22.61489162 | 26.96874574 | 24.79181868 | 0.265185089 |
| homeostatic | 9dpa | 35.15328237 | 48.0046968 | 41.57898958 | 0.449824737 |
| homeostatic | 9dpa | 509.1278829 | 484.8848042 | 497.0063435 | -0.071618679 |
| homeostatic | 9dpa | 584.0886784 | 637.6556257 | 610.8721521 | 0.126909625 |
| homeostatic | 9dpa | 135.8700754 | 130.7784148 | 133.3242451 | -0.05216041 |
| homeostatic | 9dpa | 39.45669013 | 46.95570098 | 43.20619555 | 0.245640648 |
| homeostatic | 9dpa | 13.63247155 | 34.53343714 | 24.08295434 | 1.341328489 |
| homeostatic | 9dpa | 16.97103601 | 42.94499522 | 29.95801562 | 1.340556579 |
| homeostatic | 9dpa | 9.152032789 | 23.19640455 | 16.17421867 | 1.342919709 |
| homeostatic | 9dpa | 29.08704425 | 21.35441586 | 25.22073006 | -0.437156168 |
| homeostatic | 9dpa | 29.08704425 | 21.35441586 | 25.22073006 | -0.437156168 |
| homeostatic | 9dpa | 29.08704425 | 21.35441586 | 25.22073006 | -0.437156168 |
| homeostatic | 9dpa | 16.889031 | 36.35182314 | 26.62042707 | 1.106121743 |
| homeostatic | 9dpa | 633.5597722 | 614.5297393 | 624.0447558 | -0.04209518 |
| homeostatic | 9dpa | 534.5353152 | 449.5735019 | 492.0544085 | -0.25035241 |
| homeostatic | 9dpa | 36.82242666 | 20.43750145 | 28.62996406 | -0.846815439 |
| homeostatic | 9dpa | 22.71037877 | 41.0118165 | 31.86109763 | 0.853036589 |
| homeostatic | 9dpa | 24.35391089 | 51.7982752 | 38.07609304 | 1.087753839 |
| homeostatic | 9dpa | 16.97103601 | 42.90567556 | 29.93835579 | 1.338973356 |
| homeostatic | 9dpa | 48.83251649 | 34.65973602 | 41.74612625 | -0.494943442 |
| homeostatic | 9dpa | 69.72347647 | 154.5705007 | 112.1469886 | 1.148413185 |
| homeostatic | 9dpa | 21387.41493 | 22351.64386 | 21869.52939 | 0.063694121 |
| homeostatic | 9dpa | 34.77724516 | 25.6867735 | 30.23200933 | -0.439262484 |
| homeostatic | 9dpa | 573.25509 | 625.3031587 | 599.2791243 | 0.125484168 |
| homeostatic | 9dpa | 19.0625326 | 14.17538132 | 16.61895696 | -0.426689309 |
| homeostatic | 9dpa | 34.55608948 | 39.11605345 | 36.83607146 | 0.184769606 |
| homeostatic | 9dpa | 564.4397117 | 537.2401588 | 550.8399353 | -0.069336673 |
| homeostatic | 9dpa | 20.26955217 | 37.69710432 | 28.98332824 | 0.896937063 |
| homeostatic | 9dpa | 29.75142853 | 13.6998617 | 21.72564511 | -1.119888552 |
| homeostatic | 9dpa | 36.95326949 | 27.57051037 | 32.26188993 | -0.421127421 |

| | | | | | |
|---|---|---|---|---|---|
| homeostatic | 9dpa | 362.2028717 | 204.720958 | 283.4619148 | -0.823238467 |
| homeostatic | 9dpa | 40.03905964 | 46.43141558 | 43.23523761 | 0.225884123 |
| homeostatic | 9dpa | 17.24924972 | 37.04673046 | 27.14799009 | 1.103207455 |
| homeostatic | 9dpa | 22.74141481 | 48.18495422 | 35.46318451 | 1.084439824 |
| homeostatic | 9dpa | 94.5911723 | 81.42354495 | 88.00735863 | -0.216252486 |
| homeostatic | 9dpa | 189.2447395 | 168.1838122 | 178.7142759 | -0.168664091 |
| homeostatic | 9dpa | 12.86897099 | 23.35558903 | 18.11228001 | 0.858150994 |
| homeostatic | 9dpa | 257.0819633 | 248.1473574 | 252.6146603 | -0.048049319 |
| homeostatic | 9dpa | 37.09313136 | 66.59083321 | 51.84198228 | 0.843862458 |
| homeostatic | 9dpa | 745.9314615 | 659.9389433 | 702.9352024 | -0.177350136 |
| homeostatic | 9dpa | 48.29928414 | 26.49805027 | 37.3986672 | -0.866363141 |
| homeostatic | 9dpa | 30.94677593 | 66.39372394 | 48.67024994 | 1.102176018 |
| homeostatic | 9dpa | 561.4177784 | 577.9522862 | 569.6850323 | 0.042135706 |
| homeostatic | 9dpa | 48.95392125 | 54.33215424 | 51.64303775 | 0.156089119 |
| homeostatic | 9dpa | 273.7380185 | 254.225695 | 263.9818568 | -0.105079806 |
| homeostatic | 9dpa | 286.477994 | 298.6316423 | 292.5548182 | 0.055737393 |
| homeostatic | 9dpa | 34.17876279 | 41.49667671 | 37.83771975 | 0.285159471 |
| homeostatic | 9dpa | 269.9399177 | 310.3176266 | 290.1287722 | 0.200374546 |
| homeostatic | 9dpa | 118.3976371 | 113.1961405 | 115.7968888 | -0.059002455 |
| homeostatic | 9dpa | 70.23530866 | 32.59713977 | 51.41622421 | -1.107535815 |
| homeostatic | 9dpa | 41.62238235 | 34.71247084 | 38.16742659 | -0.254140076 |
| homeostatic | 9dpa | 26.89590288 | 49.74059079 | 38.31824683 | 0.885258152 |
| homeostatic | 9dpa | 34.45455501 | 24.38670638 | 29.42063069 | -0.494773078 |
| homeostatic | 9dpa | 27.56142345 | 22.95247037 | 25.25694691 | -0.266833744 |
| homeostatic | 9dpa | 76.08219278 | 53.21561893 | 64.64890585 | -0.518120499 |
| homeostatic | 9dpa | 45.2565668 | 56.93191921 | 51.09424301 | 0.332791644 |
| homeostatic | 9dpa | 66.22776506 | 35.9578498 | 51.09280743 | -0.881888576 |
| homeostatic | 9dpa | 477.9146732 | 455.8586769 | 466.886675 | -0.06535617 |
| homeostatic | 9dpa | 177.5855613 | 187.2072633 | 182.3964123 | 0.070111492 |
| homeostatic | 9dpa | 22.30097865 | 8.862348034 | 15.58166334 | -1.335938892 |
| homeostatic | 9dpa | 27.03930516 | 30.477022 | 28.75816358 | 0.164932204 |
| homeostatic | 9dpa | 46.86822048 | 42.00071495 | 44.43446771 | -0.160807999 |
| homeostatic | 9dpa | 57.72969582 | 48.75062918 | 53.2401625 | -0.249868499 |
| homeostatic | 9dpa | 54.53315438 | 73.39080238 | 63.96197838 | 0.429538491 |
| homeostatic | 9dpa | 24.30967211 | 51.93059887 | 38.12013549 | 1.095364835 |
| homeostatic | 9dpa | 492.2661802 | 423.18719 | 457.7266851 | -0.218124399 |
| homeostatic | 9dpa | 85.17448502 | 90.11601764 | 87.64525133 | 0.08421949 |
| homeostatic | 9dpa | 34.19862865 | 73.66635311 | 53.93249088 | 1.107351772 |
| homeostatic | 9dpa | 18.18818723 | 45.79834864 | 31.99326794 | 1.332324444 |
| homeostatic | 9dpa | 551.6143289 | 505.737569 | 528.675949 | -0.126988323 |
| homeostatic | 9dpa | 12.75737904 | 27.37845776 | 20.0679184 | 1.102526238 |
| homeostatic | 9dpa | 20.97364552 | 38.22107882 | 29.59736217 | 0.865156228 |
| homeostatic | 9dpa | 20.97364552 | 38.22107882 | 29.59736217 | 0.865156228 |
| homeostatic | 9dpa | 20.97364552 | 38.22107882 | 29.59736217 | 0.865156228 |
| homeostatic | 9dpa | 95.97047516 | 104.6049475 | 100.2877113 | 0.119700929 |

| | | | | | |
|---|---|---|---|---|---|
| homeostatic | 9dpa | 16.81900473 | 36.1645435 | 26.49177412 | 1.103350901 |
| homeostatic | 9dpa | 27.36104958 | 21.46688809 | 24.41396883 | -0.337771378 |
| homeostatic | 9dpa | 1438.204422 | 1127.112604 | 1282.658513 | -0.351414099 |
| homeostatic | 9dpa | 295.2865391 | 305.9504045 | 300.6184718 | 0.051049333 |
| homeostatic | 9dpa | 11.27495874 | 28.4522946 | 19.86362667 | 1.333077522 |
| homeostatic | 9dpa | 130.2798156 | 79.64490126 | 104.9623584 | -0.708574442 |
| homeostatic | 9dpa | 122.3487813 | 116.6646609 | 119.5067211 | -0.076864689 |
| homeostatic | 9dpa | 27.96267874 | 11.1033481 | 19.53301342 | -1.332701325 |
| homeostatic | 9dpa | 24.56771069 | 9.779142658 | 17.17342667 | -1.333130074 |
| homeostatic | 9dpa | 22.81243078 | 31.55457842 | 27.1835046 | 0.472619863 |
| homeostatic | 9dpa | 23.08583267 | 27.74712886 | 25.41648077 | 0.253890379 |
| homeostatic | 9dpa | 43.46828299 | 69.06667315 | 56.26747807 | 0.667048464 |
| homeostatic | 9dpa | 343.5670272 | 361.3048073 | 352.4359173 | 0.076270705 |
| homeostatic | 9dpa | 60.88696226 | 32.75708933 | 46.8220258 | -0.89522404 |
| homeostatic | 9dpa | 100.4755818 | 86.66920272 | 93.57239226 | -0.216509906 |
| homeostatic | 9dpa | 229.053186 | 256.2444167 | 242.6488014 | 0.160162866 |
| homeostatic | 9dpa | 27.66531241 | 15.33210499 | 21.4987087 | -0.852160277 |
| homeostatic | 9dpa | 65.4318389 | 30.45708205 | 47.94446047 | -1.103429759 |
| homeostatic | 9dpa | 343.9588879 | 380.8634736 | 362.4111807 | 0.148826929 |
| homeostatic | 9dpa | 46.35322951 | 39.69459444 | 43.02391198 | -0.228379989 |
| homeostatic | 9dpa | 689.3219233 | 705.463828 | 697.3928757 | 0.033713732 |
| homeostatic | 9dpa | 21.73991074 | 39.71498886 | 30.7274498 | 0.869589544 |
| homeostatic | 9dpa | 54.09643691 | 25.43052342 | 39.76348017 | -1.087748284 |
| homeostatic | 9dpa | 167.4969807 | 198.5790454 | 183.0380131 | 0.245000538 |
| homeostatic | 9dpa | 50.60228274 | 20.16948173 | 35.38588223 | -1.329042932 |
| homeostatic | 9dpa | 88.17147552 | 75.5912649 | 81.88137021 | -0.22301368 |
| homeostatic | 9dpa | 1086.913577 | 1239.116609 | 1163.015093 | 0.189042639 |
| homeostatic | 9dpa | 24.43864345 | 28.20648614 | 26.3225648 | 0.210085068 |
| homeostatic | 9dpa | 74.20329976 | 68.7490687 | 71.47618423 | -0.110869977 |
| homeostatic | 9dpa | 14.97605366 | 37.61649071 | 26.29627218 | 1.329426511 |
| homeostatic | 9dpa | 54.5601626 | 39.55603284 | 47.05809772 | -0.463061879 |
| homeostatic | 9dpa | 141.7643569 | 175.6301002 | 158.6972285 | 0.309430058 |
| homeostatic | 9dpa | 71.95353266 | 61.25904 | 66.60628633 | -0.226113739 |
| homeostatic | 9dpa | 82.77348283 | 66.29539279 | 74.53443781 | -0.321789385 |
| homeostatic | 9dpa | 1802.854329 | 1744.532334 | 1773.693331 | -0.047244997 |
| homeostatic | 9dpa | 35.35826037 | 56.25504508 | 45.80665272 | 0.67191299 |
| homeostatic | 9dpa | 57.66304011 | 52.01433511 | 54.83868761 | -0.152153374 |
| homeostatic | 9dpa | 89.85013854 | 49.23079843 | 69.54046849 | -0.867300734 |
| homeostatic | 9dpa | 2409.922968 | 2304.723968 | 2357.323468 | -0.065304639 |
| homeostatic | 9dpa | 71.0015985 | 61.05762308 | 66.02961079 | -0.211823252 |
| homeostatic | 9dpa | 35.92131852 | 19.67525468 | 27.7982866 | -0.869446724 |
| homeostatic | 9dpa | 56.97788304 | 36.37620798 | 46.67704551 | -0.648210886 |
| homeostatic | 9dpa | 7481.382088 | 7317.00228 | 7399.192184 | -0.032360875 |
| homeostatic | 9dpa | 80.96023409 | 129.5584888 | 105.2593615 | 0.677557023 |
| homeostatic | 9dpa | 65.43279245 | 79.26759336 | 72.3501929 | 0.277073572 |

| | | | | | |
|---|---|---|---|---|---|
| homeostatic | 9dpa | 347.7088967 | 287.8624597 | 317.7856782 | -0.272247518 |
| homeostatic | 9dpa | 106.7776781 | 99.3135425 | 103.0456103 | -0.099026931 |
| homeostatic | 9dpa | 82.94574857 | 89.14540591 | 86.04557724 | 0.113493849 |
| homeostatic | 9dpa | 105.4340561 | 66.92018718 | 86.17712165 | -0.655659171 |
| homeostatic | 9dpa | 60.83937488 | 55.39562388 | 58.11749938 | -0.121889667 |
| homeostatic | 9dpa | 504.096762 | 487.3321519 | 495.714457 | -0.051922581 |
| homeostatic | 9dpa | 1329.291435 | 1392.420236 | 1360.855836 | 0.068228313 |
| homeostatic | 9dpa | 845.0423624 | 904.3220095 | 874.6821859 | 0.098251419 |
| homeostatic | 9dpa | 3356.767736 | 3186.377961 | 3271.572849 | -0.075396929 |
| homeostatic | 9dpa | 1034.292384 | 1118.988946 | 1076.640665 | 0.113945171 |
| homeostatic | 9dpa | 2018.943368 | 2101.072262 | 2060.007815 | 0.057540622 |
| homeostatic | 9dpa | 19.91477505 | 27.53133444 | 23.72305475 | 0.468306948 |
| homeostatic | 9dpa | 41.58080012 | 65.93070244 | 53.75575128 | 0.663921244 |
| homeostatic | 9dpa | 115.4915471 | 139.4579884 | 127.4747678 | 0.275689614 |
| homeostatic | 9dpa | 312.1266062 | 327.9716406 | 320.0491234 | 0.073244759 |
| homeostatic | 9dpa | 97.11383617 | 91.48629266 | 94.30006442 | -0.092351013 |
| homeostatic | 9dpa | 43.88925291 | 36.97380179 | 40.43152735 | -0.239568313 |
| homeostatic | 9dpa | 27.65146955 | 31.4712738 | 29.56137167 | 0.192405043 |
| homeostatic | 9dpa | 82.95488994 | 72.77067464 | 77.86278229 | -0.182660526 |
| homeostatic | 9dpa | 70.03212636 | 38.47514794 | 54.25363715 | -0.862307837 |
| homeostatic | 9dpa | 9.921963694 | 24.91375214 | 17.41785792 | 1.325879949 |
| homeostatic | 9dpa | 9.921963694 | 24.91375214 | 17.41785792 | 1.325879949 |
| homeostatic | 9dpa | 9.921963694 | 24.91375214 | 17.41785792 | 1.325879949 |
| homeostatic | 9dpa | 9.921963694 | 24.91375214 | 17.41785792 | 1.325879949 |
| homeostatic | 9dpa | 511.3573357 | 536.8031416 | 524.0802386 | 0.071953372 |
| homeostatic | 9dpa | 151.8953137 | 135.6326653 | 143.7639895 | -0.163517249 |
| homeostatic | 9dpa | 33.96573098 | 45.87090687 | 39.91831892 | 0.431330743 |
| homeostatic | 9dpa | 40.16459312 | 73.37811224 | 56.77135268 | 0.869567131 |
| homeostatic | 9dpa | 41.54169338 | 37.15041193 | 39.34605265 | -0.150561136 |
| homeostatic | 9dpa | 35.87282609 | 19.84467832 | 27.85875221 | -0.856648131 |
| homeostatic | 9dpa | 1661.863995 | 1719.569877 | 1690.716936 | 0.049813516 |
| homeostatic | 9dpa | 52.20357727 | 45.61328788 | 48.90843257 | -0.197975815 |
| homeostatic | 9dpa | 60.47871717 | 77.67578089 | 69.07724903 | 0.359402854 |
| homeostatic | 9dpa | 40.54309861 | 43.23551564 | 41.88930713 | 0.108610444 |
| homeostatic | 9dpa | 57.78892029 | 42.13878332 | 49.96385181 | -0.45821004 |
| homeostatic | 9dpa | 351.9885051 | 340.9125742 | 346.4505397 | -0.045073674 |
| homeostatic | 9dpa | 76.27473132 | 71.74278602 | 74.00875867 | -0.097277587 |
| homeostatic | 9dpa | 247.5954865 | 239.5144016 | 243.554944 | -0.047085644 |
| homeostatic | 9dpa | 51.15352513 | 71.62329211 | 61.38840862 | 0.485293251 |
| homeostatic | 9dpa | 13.32435899 | 23.85630759 | 18.59033329 | 0.842737296 |
| homeostatic | 9dpa | 45.60905297 | 29.19919057 | 37.40412177 | -0.639833118 |
| homeostatic | 9dpa | 58.37719466 | 80.63632672 | 69.50676069 | 0.467693465 |
| homeostatic | 9dpa | 28.25702344 | 60.66837962 | 44.46270153 | 1.101934411 |
| homeostatic | 9dpa | 150.1287092 | 121.5668191 | 135.8477641 | -0.302973623 |
| homeostatic | 9dpa | 25.63377744 | 46.79705734 | 36.21541739 | 0.86898996 |

| | | | | | |
|---|---|---|---|---|---|
| homeostatic | 9dpa | 108.0631104 | 75.70379183 | 91.88345113 | -0.513994676 |
| homeostatic | 9dpa | 17.52746342 | 43.79987166 | 30.66366754 | 1.321763055 |
| homeostatic | 9dpa | 32.43284467 | 23.3474968 | 27.89017074 | -0.471203656 |
| homeostatic | 9dpa | 27.09232718 | 22.36280523 | 24.72756621 | -0.263436906 |
| homeostatic | 9dpa | 238.0489985 | 212.2026868 | 225.1258427 | -0.168350386 |
| homeostatic | 9dpa | 26.50746853 | 13.83514845 | 20.17130849 | -0.934007208 |
| homeostatic | 9dpa | 616.7998902 | 583.6082227 | 600.2040565 | -0.078300781 |
| homeostatic | 9dpa | 27.88784495 | 32.91544614 | 30.40164554 | 0.241939916 |
| homeostatic | 9dpa | 56.49914745 | 66.14303717 | 61.32109231 | 0.225785275 |
| homeostatic | 9dpa | 79.12576317 | 74.97247855 | 77.04912086 | -0.077351173 |
| homeostatic | 9dpa | 126.2677038 | 108.7480954 | 117.5078996 | -0.217052358 |
| homeostatic | 9dpa | 42.77392321 | 39.38320591 | 41.07856456 | -0.132756583 |
| homeostatic | 9dpa | 53.89430279 | 134.4219846 | 94.15814372 | 1.31802722 |
| homeostatic | 9dpa | 103.9213721 | 114.0546229 | 108.9879975 | 0.133882871 |
| homeostatic | 9dpa | 56.38338042 | 22.59473088 | 39.48905565 | -1.318440088 |
| homeostatic | 9dpa | 89.47663132 | 96.65734482 | 93.06698807 | 0.117226147 |
| homeostatic | 9dpa | 63.9247046 | 25.67024948 | 44.79747704 | -1.317668002 |
| homeostatic | 9dpa | 47.52881525 | 39.19685519 | 43.36283522 | -0.285241779 |
| homeostatic | 9dpa | 43.31853768 | 31.28974683 | 37.30414226 | -0.469346625 |
| homeostatic | 9dpa | 30.27046645 | 16.72228161 | 23.49637403 | -0.855901868 |
| homeostatic | 9dpa | 245.6076425 | 303.0134869 | 274.3105647 | 0.302780614 |
| homeostatic | 9dpa | 23.90291254 | 59.57718748 | 41.74005001 | 1.31663833 |
| homeostatic | 9dpa | 1828.28071 | 1885.00067 | 1856.64069 | 0.045053627 |
| homeostatic | 9dpa | 82.64639622 | 113.5902192 | 98.1183077 | 0.45803374 |
| homeostatic | 9dpa | 478.3152249 | 435.9844076 | 457.1498163 | -0.132357424 |
| homeostatic | 9dpa | 22.20743364 | 40.29556524 | 31.25149944 | 0.858833532 |
| homeostatic | 9dpa | 142.7975334 | 158.3835662 | 150.5905498 | 0.146682965 |
| homeostatic | 9dpa | 258.9196122 | 236.8245966 | 247.8721044 | -0.131140127 |
| homeostatic | 9dpa | 22169.94655 | 22769.39922 | 22469.67288 | 0.038390039 |
| homeostatic | 9dpa | 193.9149525 | 77.96860748 | 135.94178 | -1.314106742 |
| homeostatic | 9dpa | 37.44679974 | 41.7143836 | 39.58059167 | 0.163986556 |
| homeostatic | 9dpa | 74.19857744 | 117.814872 | 96.00672474 | 0.667737807 |
| homeostatic | 9dpa | 106.3825528 | 57.64804317 | 82.01529797 | -0.884164062 |
| homeostatic | 9dpa | 63.48644528 | 78.41706528 | 70.95175528 | 0.30689072 |
| homeostatic | 9dpa | 86.08187273 | 62.805498 | 74.44368536 | -0.453846545 |
| homeostatic | 9dpa | 68.29397333 | 61.28378077 | 64.78887705 | -0.159212972 |
| homeostatic | 9dpa | 23.37273901 | 58.10437385 | 40.73855643 | 1.314652577 |
| homeostatic | 9dpa | 28.84985012 | 11.61273191 | 20.23129101 | -1.316521189 |
| homeostatic | 9dpa | 172.0739687 | 236.2233241 | 204.1486464 | 0.457732077 |
| homeostatic | 9dpa | 98.84551327 | 88.42882558 | 93.63716942 | -0.16113574 |
| homeostatic | 9dpa | 40.9960643 | 65.27082549 | 53.1334449 | 0.670614469 |
| homeostatic | 9dpa | 9.353924863 | 20.15258267 | 14.75325377 | 1.106765113 |
| homeostatic | 9dpa | 61.85779065 | 78.36545396 | 70.11162231 | 0.339984315 |
| homeostatic | 9dpa | 30.83335547 | 12.35552777 | 21.59444162 | -1.315605409 |
| homeostatic | 9dpa | 28.54899012 | 25.3239155 | 26.93645281 | -0.191172998 |

| | | | | | |
|---|---|---|---|---|---|
| homeostatic | 9dpa | 2181.364547 | 2253.254531 | 2217.309539 | 0.046890199 |
| homeostatic | 9dpa | 62.1545814 | 39.41986612 | 50.78722376 | -0.657681523 |
| homeostatic | 9dpa | 30.66008705 | 64.45929392 | 47.55969049 | 1.072524599 |
| homeostatic | 9dpa | 121.6847786 | 103.2538301 | 112.4693043 | -0.236177843 |
| homeostatic | 9dpa | 1545.768874 | 1586.054516 | 1565.911695 | 0.038631073 |
| homeostatic | 9dpa | 834.5803181 | 872.7915096 | 853.6859139 | 0.063828921 |
| homeostatic | 9dpa | 107.5325388 | 91.5393558 | 99.53594732 | -0.231197428 |
| homeostatic | 9dpa | 36.0028118 | 56.78828511 | 46.39554846 | 0.657955038 |
| homeostatic | 9dpa | 119.9837015 | 168.6129101 | 144.2983058 | 0.49001849 |
| homeostatic | 9dpa | 53.61195712 | 25.36465127 | 39.48830419 | -1.082060577 |
| homeostatic | 9dpa | 39.34752579 | 33.74837852 | 36.54795216 | -0.225372845 |
| homeostatic | 9dpa | 48597.12104 | 53105.67578 | 50851.39841 | 0.128005628 |
| homeostatic | 9dpa | 72.43871713 | 61.702261 | 67.07048907 | -0.235422881 |
| homeostatic | 9dpa | 72.43871713 | 61.702261 | 67.07048907 | -0.235422881 |
| homeostatic | 9dpa | 72.43871713 | 61.702261 | 67.07048907 | -0.235422881 |
| homeostatic | 9dpa | 33.5325064 | 31.21168492 | 32.37209566 | -0.108157673 |
| homeostatic | 9dpa | 22.09908474 | 8.849229351 | 15.47415705 | -1.315462227 |
| homeostatic | 9dpa | 44.57539204 | 61.22624283 | 52.90081743 | 0.460848285 |
| homeostatic | 9dpa | 88.78995028 | 82.24170685 | 85.51582856 | -0.100417895 |
| homeostatic | 9dpa | 47.65367489 | 70.25937537 | 58.95652513 | 0.560998208 |
| homeostatic | 9dpa | 54.68253704 | 46.86033604 | 50.77143654 | -0.229156792 |
| homeostatic | 9dpa | 34.36596065 | 28.24450767 | 31.30523416 | -0.266283369 |
| homeostatic | 9dpa | 24.79263162 | 13.60016906 | 19.19640034 | -0.863081514 |
| homeostatic | 9dpa | 560.6412487 | 513.4583287 | 537.0497887 | -0.12673207 |
| homeostatic | 9dpa | 34.42796555 | 52.68906501 | 43.55851528 | 0.614088699 |
| homeostatic | 9dpa | 26.74912727 | 12.52952653 | 19.6393269 | -1.098594762 |
| homeostatic | 9dpa | 35.06778369 | 24.65232688 | 29.86005528 | -0.502082499 |
| homeostatic | 9dpa | 318.8459208 | 282.2913586 | 300.5686397 | -0.178039121 |
| homeostatic | 9dpa | 74.0105485 | 150.0262233 | 112.0183859 | 1.019302735 |
| homeostatic | 9dpa | 129.809245 | 164.4942651 | 147.151755 | 0.339638897 |
| homeostatic | 9dpa | 67.77021379 | 62.107763 | 64.93898839 | -0.116377803 |
| homeostatic | 9dpa | 955.6558098 | 927.6440659 | 941.6499379 | -0.043452595 |
| homeostatic | 9dpa | 635.5026014 | 663.9073555 | 649.7049785 | 0.062372515 |
| homeostatic | 9dpa | 38.24562507 | 24.15040539 | 31.19801523 | -0.665443657 |
| homeostatic | 9dpa | 504.2975038 | 535.8448739 | 520.0711889 | 0.089196336 |
| homeostatic | 9dpa | 70.65661075 | 81.10460624 | 75.8806085 | 0.197904788 |
| homeostatic | 9dpa | 38.68799442 | 18.21378489 | 28.45088966 | -1.086372403 |
| homeostatic | 9dpa | 60.78810219 | 80.52841894 | 70.65826057 | 0.405124704 |
| homeostatic | 9dpa | 266.1612616 | 288.7357696 | 277.4485156 | 0.116545402 |
| homeostatic | 9dpa | 70.18928282 | 75.33428853 | 72.76178568 | 0.092642653 |
| homeostatic | 9dpa | 319.6496455 | 355.1896158 | 337.4196306 | 0.150156987 |
| homeostatic | 9dpa | 44.3060706 | 36.84768711 | 40.57687886 | -0.263439929 |
| homeostatic | 9dpa | 56.69038526 | 41.47078397 | 49.08058461 | -0.450670396 |
| homeostatic | 9dpa | 19.0165051 | 24.89700541 | 21.95675526 | 0.376723015 |
| homeostatic | 9dpa | 179.8610565 | 191.760078 | 185.8105672 | 0.095299238 |

| | | | | | |
|---|---|---|---|---|---|
| homeostatic | 9dpa | 9.181052269 | 19.71435747 | 14.44770487 | 1.10474325 |
| homeostatic | 9dpa | 62.78372814 | 29.72005329 | 46.25189072 | -1.076760743 |
| homeostatic | 9dpa | 77.1863635 | 83.17831353 | 80.18233851 | 0.105246641 |
| homeostatic | 9dpa | 251.4420747 | 259.1648852 | 255.30348 | 0.048114101 |
| homeostatic | 9dpa | 22.67866398 | 40.77707493 | 31.72786946 | 0.845758415 |
| homeostatic | 9dpa | 302.0584765 | 265.0262288 | 283.5423526 | -0.188014608 |
| homeostatic | 9dpa | 703.1137318 | 758.9584701 | 731.0361009 | 0.109857393 |
| homeostatic | 9dpa | 40.9146837 | 30.13561249 | 35.52514809 | -0.439779435 |
| homeostatic | 9dpa | 79.40057557 | 94.51657732 | 86.95857645 | 0.251338326 |
| homeostatic | 9dpa | 19.7557751 | 35.79046709 | 27.77312109 | 0.855050477 |
| homeostatic | 9dpa | 62.27356821 | 29.44184598 | 45.85770709 | -1.081133027 |
| homeostatic | 9dpa | 156.2510105 | 190.2288988 | 173.2399547 | 0.285051395 |
| homeostatic | 9dpa | 16.87505533 | 20.6479486 | 18.76150196 | 0.294989272 |
| homeostatic | 9dpa | 37.88811067 | 34.02984635 | 35.95897851 | -0.158007428 |
| homeostatic | 9dpa | 9.429367116 | 23.36337114 | 16.39636913 | 1.310180027 |
| homeostatic | 9dpa | 32.7437177 | 23.65072649 | 28.1972221 | -0.466934167 |
| homeostatic | 9dpa | 54.0946039 | 49.16357809 | 51.629091 | -0.131867165 |
| homeostatic | 9dpa | 76.73959637 | 70.57466532 | 73.65713085 | -0.108425614 |
| homeostatic | 9dpa | 302.9067045 | 369.2239682 | 336.0653364 | 0.28631381 |
| homeostatic | 9dpa | 54.08346458 | 85.33127659 | 69.70737059 | 0.65735418 |
| homeostatic | 9dpa | 86.58007645 | 48.01187126 | 67.29597386 | -0.849099039 |
| homeostatic | 9dpa | 21.66820859 | 8.740933609 | 15.2045711 | -1.309926122 |
| homeostatic | 9dpa | 35.17494614 | 39.86266394 | 37.51880504 | 0.186316486 |
| homeostatic | 9dpa | 1019.538381 | 941.016902 | 980.2776415 | -0.115247539 |
| homeostatic | 9dpa | 25.59112956 | 30.28042442 | 27.93577699 | 0.236806042 |
| homeostatic | 9dpa | 337.5612854 | 390.5359687 | 364.048627 | 0.210047883 |
| homeostatic | 9dpa | 23.11190322 | 31.6028086 | 27.35735591 | 0.454032076 |
| homeostatic | 9dpa | 215.4200701 | 241.8670257 | 228.6435479 | 0.167438355 |
| homeostatic | 9dpa | 98.44136681 | 243.1212042 | 170.7812855 | 1.30438213 |
| homeostatic | 9dpa | 212.2053492 | 228.7744666 | 220.4899079 | 0.108536715 |
| homeostatic | 9dpa | 34.08613437 | 28.77486769 | 31.43050103 | -0.231254563 |
| homeostatic | 9dpa | 20.19491277 | 24.1308747 | 22.16289374 | 0.259073328 |
| homeostatic | 9dpa | 247.8787704 | 203.9873903 | 225.9330803 | -0.281365129 |
| homeostatic | 9dpa | 40.06452062 | 55.02443047 | 47.54447554 | 0.46084884 |
| homeostatic | 9dpa | 1311.675512 | 1263.624831 | 1287.650171 | -0.05374567 |
| homeostatic | 9dpa | 42.19641592 | 19.92968325 | 31.06304959 | -1.083019237 |
| homeostatic | 9dpa | 33.63734392 | 21.07201357 | 27.35467875 | -0.671238136 |
| homeostatic | 9dpa | 1454.097233 | 1384.479428 | 1419.288331 | -0.07163253 |
| homeostatic | 9dpa | 3354.581045 | 3443.451466 | 3399.016256 | 0.037226141 |
| homeostatic | 9dpa | 336.1292072 | 227.4387554 | 281.7839813 | -0.563119901 |
| homeostatic | 9dpa | 89.69282153 | 96.80703145 | 93.24992649 | 0.113395419 |
| homeostatic | 9dpa | 75.09881253 | 95.8689509 | 85.48388172 | 0.35133678 |
| homeostatic | 9dpa | 25.17378484 | 28.48999505 | 26.83188995 | 0.161220738 |
| homeostatic | 9dpa | 77.61736052 | 73.59528933 | 75.60632492 | -0.081639098 |
| homeostatic | 9dpa | 28.66556374 | 18.73051222 | 23.69803798 | -0.608592641 |

| | | | | | |
|---|---|---|---|---|---|
| homeostatic | 9dpa | 1035.331991 | 1010.450791 | 1022.891391 | -0.03432964 |
| homeostatic | 9dpa | 486.3676805 | 470.4576079 | 478.4126442 | -0.051810908 |
| homeostatic | 9dpa | 21.86259514 | 13.65958962 | 17.76109238 | -0.680458653 |
| homeostatic | 9dpa | 59.66120741 | 28.12059189 | 43.89089965 | -1.086686442 |
| homeostatic | 9dpa | 53.88650014 | 86.16640532 | 70.02645273 | 0.677956005 |
| homeostatic | 9dpa | 39.79421656 | 44.97701592 | 42.38561624 | 0.15965369 |
| homeostatic | 9dpa | 49.4789445 | 54.96978024 | 52.22436237 | 0.150237803 |
| homeostatic | 9dpa | 28.53704019 | 11.52069482 | 20.0288675 | -1.30493249 |
| homeostatic | 9dpa | 40.6103759 | 72.99684927 | 56.80361258 | 0.845787946 |
| homeostatic | 9dpa | 58.16982078 | 44.04587661 | 51.10784869 | -0.396851949 |
| homeostatic | 9dpa | 558.2192591 | 569.9964511 | 564.1078551 | 0.034244973 |
| homeostatic | 9dpa | 36.08401161 | 57.65629349 | 46.87015255 | 0.677328012 |
| homeostatic | 9dpa | 17.94623798 | 31.8654539 | 24.90584594 | 0.828780188 |
| homeostatic | 9dpa | 55872.65138 | 59241.46688 | 57557.05913 | 0.084467133 |
| homeostatic | 9dpa | 178.9678853 | 156.247044 | 167.6074647 | -0.192639221 |
| homeostatic | 9dpa | 300.2586396 | 274.2890219 | 287.2738307 | -0.127557362 |
| homeostatic | 9dpa | 588.2359703 | 531.5676086 | 559.9017895 | -0.147930277 |
| homeostatic | 9dpa | 88.32233499 | 84.20686885 | 86.26460192 | -0.074087418 |
| homeostatic | 9dpa | 86.83422078 | 111.0118442 | 98.92303251 | 0.355002618 |
| homeostatic | 9dpa | 53.55810299 | 30.29743679 | 41.92776989 | -0.820517469 |
| homeostatic | 9dpa | 161.3174685 | 146.0562951 | 153.6868818 | -0.144162223 |
| homeostatic | 9dpa | 70.35276903 | 51.25340176 | 60.80308539 | -0.459193622 |
| homeostatic | 9dpa | 49.66600046 | 20.16948173 | 34.9177411 | -1.302047422 |
| homeostatic | 9dpa | 302.4694965 | 330.1902966 | 316.3298965 | 0.125740205 |
| homeostatic | 9dpa | 32.66022341 | 36.84862764 | 34.75442552 | 0.176419575 |
| homeostatic | 9dpa | 186.552334 | 166.5276867 | 176.5400104 | -0.160864423 |
| homeostatic | 9dpa | 102.1535587 | 64.55310814 | 83.35333343 | -0.663821247 |
| homeostatic | 9dpa | 559.0895167 | 610.6424774 | 584.865997 | 0.128158602 |
| homeostatic | 9dpa | 19.17502624 | 34.09252446 | 26.63377535 | 0.830441005 |
| homeostatic | 9dpa | 52.73617086 | 34.37669322 | 43.55643204 | -0.61694851 |
| homeostatic | 9dpa | 46.42374832 | 52.54800786 | 49.48587809 | 0.181598582 |
| homeostatic | 9dpa | 37.25426238 | 66.93271235 | 52.09348736 | 0.844856543 |
| homeostatic | 9dpa | 94.55071059 | 115.9450283 | 105.2478695 | 0.29274378 |
| homeostatic | 9dpa | 34.26605712 | 28.7286848 | 31.49737096 | -0.266465307 |
| homeostatic | 9dpa | 182.3632044 | 188.7097555 | 185.53648 | 0.055620693 |
| homeostatic | 9dpa | 28.58861995 | 15.96931835 | 22.27896915 | -0.83823985 |
| homeostatic | 9dpa | 29.60197458 | 25.834974 | 27.71847429 | -0.189866368 |
| homeostatic | 9dpa | 35.57113045 | 63.61539411 | 49.59326228 | 0.838065587 |
| homeostatic | 9dpa | 140.1779047 | 191.247264 | 165.7125843 | 0.448024217 |
| homeostatic | 9dpa | 27.74429843 | 50.36077459 | 39.05253651 | 0.85924396 |
| homeostatic | 9dpa | 42.5085471 | 67.051192 | 54.77986955 | 0.65816948 |
| homeostatic | 9dpa | 45.11574443 | 52.21126453 | 48.66350448 | 0.209176269 |
| homeostatic | 9dpa | 239.0499587 | 175.5399632 | 207.2949609 | -0.445251497 |
| homeostatic | 9dpa | 39.64004262 | 29.74969207 | 34.69486734 | -0.417768339 |
| homeostatic | 9dpa | 86.93181975 | 93.12628869 | 90.02905422 | 0.106111615 |

| | | | | | |
|---|---|---|---|---|---|
| homeostatic | 9dpa | 61.33274575 | 43.84435656 | 52.58855115 | -0.487963749 |
| homeostatic | 9dpa | 113.0417419 | 107.6881332 | 110.3649375 | -0.074937641 |
| homeostatic | 9dpa | 30.83214299 | 22.89434542 | 26.8632442 | -0.430862015 |
| homeostatic | 9dpa | 784.8007766 | 766.0624692 | 775.4316229 | -0.032805547 |
| homeostatic | 9dpa | 39.51974184 | 42.76783996 | 41.1437909 | 0.119389654 |
| homeostatic | 9dpa | 110.1423388 | 79.46055341 | 94.80144609 | -0.469760486 |
| homeostatic | 9dpa | 19.64758616 | 34.88760069 | 27.26759342 | 0.828981422 |
| homeostatic | 9dpa | 35.95048642 | 38.88833169 | 37.41940906 | 0.104522726 |
| homeostatic | 9dpa | 387.5350749 | 404.4847387 | 396.0099068 | 0.064089533 |
| homeostatic | 9dpa | 49.79344013 | 32.00656506 | 40.90000259 | -0.637402631 |
| homeostatic | 9dpa | 6472.95977 | 6307.935786 | 6390.447778 | -0.037203646 |
| homeostatic | 9dpa | 124.3819726 | 106.9113734 | 115.646673 | -0.214509842 |
| homeostatic | 9dpa | 316.8486439 | 269.7472704 | 293.2979572 | -0.231902589 |
| homeostatic | 9dpa | 135.0302277 | 120.759987 | 127.8951073 | -0.160438649 |
| homeostatic | 9dpa | 160.9567258 | 190.8521667 | 175.9044463 | 0.243886427 |
| homeostatic | 9dpa | 31.86453121 | 25.8697224 | 28.8671268 | -0.303640653 |
| homeostatic | 9dpa | 44.44050594 | 24.66018924 | 34.55034759 | -0.849557321 |
| homeostatic | 9dpa | 126.5886172 | 118.6744743 | 122.6315457 | -0.092996601 |
| homeostatic | 9dpa | 29.74773246 | 26.35584169 | 28.05178707 | -0.176100387 |
| homeostatic | 9dpa | 189.5344738 | 179.842246 | 184.6883599 | -0.077240413 |
| homeostatic | 9dpa | 87.17249773 | 69.87885331 | 78.52567552 | -0.316292678 |
| homeostatic | 9dpa | 345.9096186 | 326.3859433 | 336.147781 | -0.081118919 |
| homeostatic | 9dpa | 30.91425802 | 33.29592267 | 32.10509034 | 0.106918779 |
| homeostatic | 9dpa | 102.8970739 | 48.42531685 | 75.66119535 | -1.087455513 |
| homeostatic | 9dpa | 32.27092948 | 41.18120838 | 36.72606893 | 0.346876154 |
| homeostatic | 9dpa | 1650.698189 | 1576.371846 | 1613.535018 | -0.066676831 |
| homeostatic | 9dpa | 68.7946209 | 54.4456896 | 61.62015525 | -0.334029997 |
| homeostatic | 9dpa | 15.57996749 | 33.06289835 | 24.32143292 | 1.086135528 |
| homeostatic | 9dpa | 27.54315681 | 67.5971235 | 47.57014016 | 1.295970043 |
| homeostatic | 9dpa | 86.67890613 | 175.4994146 | 131.0891604 | 1.017966924 |
| homeostatic | 9dpa | 195.6927432 | 176.166956 | 185.9298496 | -0.152936831 |
| homeostatic | 9dpa | 3365.943444 | 3206.030857 | 3285.987151 | -0.069733021 |
| homeostatic | 9dpa | 52.94068271 | 49.02464376 | 50.98266323 | -0.106521782 |
| homeostatic | 9dpa | 383.055448 | 424.212934 | 403.634191 | 0.145108543 |
| homeostatic | 9dpa | 150.6421973 | 166.9293705 | 158.7857839 | 0.151255078 |
| homeostatic | 9dpa | 25.76607242 | 16.60732291 | 21.18669766 | -0.633849011 |
| homeostatic | 9dpa | 45.25328743 | 41.10509359 | 43.17919051 | -0.144913489 |
| homeostatic | 9dpa | 20.79234068 | 24.83941218 | 22.81587643 | 0.258766266 |
| homeostatic | 9dpa | 44.32518826 | 31.91391719 | 38.11955273 | -0.477531329 |
| homeostatic | 9dpa | 29.60277519 | 22.14983072 | 25.87630295 | -0.41941488 |
| homeostatic | 9dpa | 72.75303703 | 149.0027893 | 110.8779131 | 1.03403669 |
| homeostatic | 9dpa | 65728.19531 | 68964.05954 | 67346.12743 | 0.069336564 |
| homeostatic | 9dpa | 14.0275029 | 29.40223541 | 21.71486915 | 1.067946146 |
| homeostatic | 9dpa | 167.4220528 | 149.9126722 | 158.6673625 | -0.159495744 |
| homeostatic | 9dpa | 9474.420076 | 9697.844201 | 9586.132139 | 0.033630465 |

| | | | | | |
|---|---|---|---|---|---|
| homeostatic | 9dpa | 165.5777006 | 158.6178083 | 162.0977544 | -0.063249098 |
| homeostatic | 9dpa | 891.465121 | 817.6286315 | 854.5468763 | -0.125616755 |
| homeostatic | 9dpa | 91.28171399 | 74.88962724 | 83.08567061 | -0.28191695 |
| homeostatic | 9dpa | 18.81895257 | 33.30473643 | 26.0618445 | 0.823050983 |
| homeostatic | 9dpa | 35.67916744 | 32.92212692 | 34.30064718 | -0.119698911 |
| homeostatic | 9dpa | 36.58117598 | 43.22445175 | 39.90281387 | 0.235824209 |
| homeostatic | 9dpa | 202.9201117 | 213.2273322 | 208.0737219 | 0.064716723 |
| homeostatic | 9dpa | 46.66743603 | 52.08790299 | 49.37766951 | 0.163902344 |
| homeostatic | 9dpa | 58.11276381 | 79.5318783 | 68.82232106 | 0.452616419 |
| homeostatic | 9dpa | 5669.293151 | 5918.537257 | 5793.915204 | 0.062390181 |
| homeostatic | 9dpa | 22.47495299 | 25.72277238 | 24.09886268 | 0.19595486 |
| homeostatic | 9dpa | 928.3741596 | 991.2744684 | 959.824314 | 0.094793457 |
| homeostatic | 9dpa | 44.56413197 | 53.06291906 | 48.81352551 | 0.244487417 |
| homeostatic | 9dpa | 41.28363949 | 44.39653204 | 42.84008577 | 0.094509019 |
| homeostatic | 9dpa | 22.11010326 | 25.85818434 | 23.9841438 | 0.213839568 |
| homeostatic | 9dpa | 108.7190407 | 123.8463169 | 116.2826788 | 0.186599928 |
| homeostatic | 9dpa | 106.6612564 | 97.46020081 | 102.0607286 | -0.137309174 |
| homeostatic | 9dpa | 35.57794859 | 45.89328542 | 40.73561701 | 0.368351523 |
| homeostatic | 9dpa | 33.35750451 | 61.74145049 | 47.5494775 | 0.889887904 |
| homeostatic | 9dpa | 120.7624478 | 150.3341206 | 135.5482842 | 0.315004628 |
| homeostatic | 9dpa | 15163.32547 | 17971.984 | 16567.65474 | 0.245147558 |
| homeostatic | 9dpa | 22.06438413 | 12.31723283 | 17.19080848 | -0.847239475 |
| homeostatic | 9dpa | 79.40570938 | 88.45701315 | 83.93136126 | 0.161813412 |
| homeostatic | 9dpa | 26.82439002 | 41.8117156 | 34.31805281 | 0.641381792 |
| homeostatic | 9dpa | 122.1908484 | 174.1077813 | 148.1493149 | 0.510993138 |
| homeostatic | 9dpa | 38.30690142 | 24.95682147 | 31.63186145 | -0.621114147 |
| homeostatic | 9dpa | 220.5445129 | 201.1734075 | 210.8589602 | -0.133107781 |
| homeostatic | 9dpa | 13.78528459 | 21.44900551 | 17.61714505 | 0.638164415 |
| homeostatic | 9dpa | 226.4482986 | 219.5518148 | 223.0000567 | -0.051439839 |
| homeostatic | 9dpa | 77.90655087 | 55.27771793 | 66.5921344 | -0.492220626 |
| homeostatic | 9dpa | 427.6455784 | 412.2800602 | 419.9628193 | -0.047619795 |
| homeostatic | 9dpa | 33.24218475 | 40.61991782 | 36.93105129 | 0.282964232 |
| homeostatic | 9dpa | 24.19330619 | 15.39501267 | 19.79415943 | -0.649483571 |
| homeostatic | 9dpa | 133.6143933 | 114.0638875 | 123.8391404 | -0.226696709 |
| homeostatic | 9dpa | 272.7858417 | 241.6044683 | 257.195155 | -0.173221067 |
| homeostatic | 9dpa | 37.61237474 | 20.69190568 | 29.15214021 | -0.863080209 |
| homeostatic | 9dpa | 306.2615654 | 293.7412684 | 300.0014169 | -0.064018202 |
| homeostatic | 9dpa | 37.89067134 | 54.11176919 | 46.00122026 | 0.512966329 |
| homeostatic | 9dpa | 139.7357949 | 129.9729688 | 134.8543818 | -0.107613625 |
| homeostatic | 9dpa | 88.86407931 | 79.76888199 | 84.31648065 | -0.150503087 |
| homeostatic | 9dpa | 30.70664624 | 25.01683299 | 27.86173961 | -0.288871978 |
| homeostatic | 9dpa | 215.7665983 | 234.5749453 | 225.1707718 | 0.122195965 |
| homeostatic | 9dpa | 270.1017399 | 262.8997463 | 266.5007431 | -0.040393601 |
| homeostatic | 9dpa | 165.1009197 | 150.5573717 | 157.8291457 | -0.134840146 |
| homeostatic | 9dpa | 40.51105756 | 35.287278 | 37.89916778 | -0.195649244 |

| | | | | | |
|---|---|---|---|---|---|
| homeostatic | 9dpa | 189.6010227 | 214.3138228 | 201.9574227 | 0.172867532 |
| homeostatic | 9dpa | 60.68251495 | 77.14798107 | 68.91524801 | 0.34336706 |
| homeostatic | 9dpa | 67.89678707 | 75.72786279 | 71.81232493 | 0.150569085 |
| homeostatic | 9dpa | 53.02217092 | 58.81235941 | 55.91726517 | 0.154217324 |
| homeostatic | 9dpa | 61.38755986 | 55.10809655 | 58.2478282 | -0.161606117 |
| homeostatic | 9dpa | 151.7883491 | 136.4830793 | 144.1357142 | -0.156768095 |
| homeostatic | 9dpa | 51.92295503 | 43.67982131 | 47.80138817 | -0.251566572 |
| homeostatic | 9dpa | 50.70411675 | 41.20653899 | 45.95532787 | -0.295133451 |
| homeostatic | 9dpa | 49.92017885 | 104.4983892 | 77.20928405 | 1.066296021 |
| homeostatic | 9dpa | 38.26792048 | 20.56871417 | 29.41831733 | -0.898352659 |
| homeostatic | 9dpa | 33.54375452 | 51.77818957 | 42.66097205 | 0.624331499 |
| homeostatic | 9dpa | 21.83289497 | 34.4686044 | 28.15074969 | 0.657106759 |
| homeostatic | 9dpa | 262.3449461 | 311.4471621 | 286.8960541 | 0.246725722 |
| homeostatic | 9dpa | 43.23579206 | 91.12094704 | 67.17836955 | 1.075340416 |
| homeostatic | 9dpa | 162.0074272 | 184.6958265 | 173.3516269 | 0.187029989 |
| homeostatic | 9dpa | 28.6931114 | 20.2942362 | 24.4936738 | -0.503479923 |
| homeostatic | 9dpa | 89.97434327 | 97.5024033 | 93.73837328 | 0.118486749 |
| homeostatic | 9dpa | 162.5179156 | 395.5182484 | 279.018082 | 1.283205256 |
| homeostatic | 9dpa | 24.6368202 | 16.16696977 | 20.40189499 | -0.607761731 |
| homeostatic | 9dpa | 36.96014409 | 40.70765281 | 38.83389845 | 0.133151447 |
| homeostatic | 9dpa | 17.13793729 | 35.64707227 | 26.39250478 | 1.054684269 |
| homeostatic | 9dpa | 76.43408474 | 69.35635912 | 72.89522193 | -0.133476408 |
| homeostatic | 9dpa | 500.1257992 | 480.640989 | 490.3833941 | -0.058540562 |
| homeostatic | 9dpa | 43.32971656 | 24.50053769 | 33.91512713 | -0.821038868 |
| homeostatic | 9dpa | 76.92373375 | 66.57120167 | 71.74746771 | -0.205364486 |
| homeostatic | 9dpa | 121.855813 | 88.53874214 | 105.1972776 | -0.460325555 |
| homeostatic | 9dpa | 18.16237431 | 32.19196777 | 25.17717104 | 0.828121128 |
| homeostatic | 9dpa | 55.10954267 | 68.31355844 | 61.71155055 | 0.307739445 |
| homeostatic | 9dpa | 77.72859481 | 74.16573274 | 75.94716378 | -0.06990926 |
| homeostatic | 9dpa | 80.59687832 | 62.74327566 | 71.67007699 | -0.363087316 |
| homeostatic | 9dpa | 726.4250469 | 714.3444648 | 720.3847559 | -0.028620413 |
| homeostatic | 9dpa | 68.21797192 | 32.7413632 | 50.47966756 | -1.059361217 |
| homeostatic | 9dpa | 82.73479844 | 34.01040829 | 58.37260336 | -1.282912442 |
| homeostatic | 9dpa | 59.09496449 | 51.6455698 | 55.37026714 | -0.191245494 |
| homeostatic | 9dpa | 584.1287195 | 613.3403802 | 598.7345499 | 0.070340567 |
| homeostatic | 9dpa | 400.9308649 | 388.878868 | 394.9048664 | -0.040696938 |
| homeostatic | 9dpa | 179.2439478 | 196.9444322 | 188.09419 | 0.132661331 |
| homeostatic | 9dpa | 17.58893564 | 42.84297626 | 30.21595595 | 1.28400179 |
| homeostatic | 9dpa | 144.127699 | 136.8589549 | 140.4933269 | -0.073714575 |
| homeostatic | 9dpa | 277.1938523 | 264.1893645 | 270.6916084 | -0.069859216 |
| homeostatic | 9dpa | 17.24045835 | 36.09710765 | 26.668783 | 1.066849984 |
| homeostatic | 9dpa | 19.28357424 | 23.18958785 | 21.23658105 | 0.266422176 |
| homeostatic | 9dpa | 205.5499203 | 229.0973877 | 217.323654 | 0.157907482 |
| homeostatic | 9dpa | 17.060603 | 26.5859522 | 21.8232776 | 0.635469604 |
| homeostatic | 9dpa | 76.93219154 | 43.67332592 | 60.30275873 | -0.81582177 |

| | | | | | |
|---|---|---|---|---|---|
| homeostatic | 9dpa | 145.7048025 | 162.6476451 | 154.1762238 | 0.160319561 |
| homeostatic | 9dpa | 42.01684028 | 65.47069337 | 53.74376682 | 0.640710882 |
| homeostatic | 9dpa | 110.9787876 | 93.84304214 | 102.4109149 | -0.245528605 |
| homeostatic | 9dpa | 101.1046021 | 88.20938357 | 94.65699282 | -0.193223925 |
| homeostatic | 9dpa | 1725.464213 | 1810.698113 | 1768.081163 | 0.070766959 |
| homeostatic | 9dpa | 26.60392026 | 15.00061515 | 20.80226771 | -0.821578189 |
| homeostatic | 9dpa | 79.14031733 | 70.45321878 | 74.79676805 | -0.162772033 |
| homeostatic | 9dpa | 78.91769153 | 49.87329291 | 64.39549222 | -0.663560365 |
| homeostatic | 9dpa | 28.33414657 | 37.24010145 | 32.78712401 | 0.389289677 |
| homeostatic | 9dpa | 139.3724314 | 124.1620552 | 131.7672433 | -0.16454344 |
| homeostatic | 9dpa | 131.760953 | 98.12906699 | 114.94501 | -0.42476358 |
| homeostatic | 9dpa | 24.87054321 | 21.40863823 | 23.13959072 | -0.229579203 |
| homeostatic | 9dpa | 32.56091078 | 50.26392547 | 41.41241813 | 0.626729069 |
| homeostatic | 9dpa | 31.11806775 | 17.65053138 | 24.38429956 | -0.813568782 |
| homeostatic | 9dpa | 57.52230706 | 71.39245991 | 64.45738348 | 0.311675634 |
| homeostatic | 9dpa | 54.06766428 | 38.82716514 | 46.44741471 | -0.476375512 |
| homeostatic | 9dpa | 33.2182601 | 29.33982278 | 31.27904144 | -0.187445069 |
| homeostatic | 9dpa | 52.64918991 | 72.36907746 | 62.50913368 | 0.461636392 |
| homeostatic | 9dpa | 30.53315731 | 54.37309002 | 42.45312367 | 0.832614485 |
| homeostatic | 9dpa | 98.36707458 | 106.8453686 | 102.6062216 | 0.121644339 |
| homeostatic | 9dpa | 49.11296718 | 41.06846722 | 45.0907172 | -0.256934861 |
| homeostatic | 9dpa | 89.28227651 | 100.7664384 | 95.02435746 | 0.173433997 |
| homeostatic | 9dpa | 99.74680774 | 87.52641894 | 93.63661334 | -0.19375924 |
| homeostatic | 9dpa | 25.82615766 | 53.72385396 | 39.77500581 | 1.056885563 |
| homeostatic | 9dpa | 8.624624859 | 20.94547056 | 14.78504771 | 1.28263647 |
| homeostatic | 9dpa | 46.05713983 | 40.17529148 | 43.11621566 | -0.197871355 |
| homeostatic | 9dpa | 27.06347425 | 23.6136629 | 25.33856857 | -0.185745327 |
| homeostatic | 9dpa | 2568.554445 | 2320.388511 | 2444.471478 | -0.146815487 |
| homeostatic | 9dpa | 121.4400856 | 131.3610705 | 126.4005781 | 0.115524702 |
| homeostatic | 9dpa | 33.42818061 | 30.10012668 | 31.76415365 | -0.128676109 |
| homeostatic | 9dpa | 172.3946741 | 152.1456155 | 162.2701448 | -0.180379721 |
| homeostatic | 9dpa | 590.4514386 | 606.133226 | 598.2923323 | 0.038204945 |
| homeostatic | 9dpa | 39.79223149 | 36.08797306 | 37.94010228 | -0.144769122 |
| homeostatic | 9dpa | 24.61571513 | 38.35131114 | 31.48351313 | 0.637324584 |
| homeostatic | 9dpa | 24.61571513 | 38.35131114 | 31.48351313 | 0.637324584 |
| homeostatic | 9dpa | 17.29697598 | 26.53188034 | 21.91442816 | 0.616056561 |
| homeostatic | 9dpa | 265.48393 | 242.9869971 | 254.2354635 | -0.125320095 |
| homeostatic | 9dpa | 21.65551716 | 44.5872888 | 33.12140298 | 1.042688802 |
| homeostatic | 9dpa | 2916.048506 | 3029.24206 | 2972.645283 | 0.055692903 |
| homeostatic | 9dpa | 55.43516974 | 31.55145356 | 43.49331165 | -0.811627063 |
| homeostatic | 9dpa | 82.97516691 | 52.74600019 | 67.86058355 | -0.653247697 |
| homeostatic | 9dpa | 18.49851011 | 11.4347229 | 14.96661651 | -0.694913762 |
| homeostatic | 9dpa | 861.361993 | 814.6653977 | 838.0136953 | -0.079622559 |
| homeostatic | 9dpa | 50.63451218 | 37.02447265 | 43.82949242 | -0.455955309 |
| homeostatic | 9dpa | 52.2051355 | 60.15085987 | 56.17799768 | 0.204859716 |

| | | | | | |
|---|---|---|---|---|---|
| homeostatic | 9dpa | 223.4795529 | 238.4268116 | 230.9531822 | 0.092755654 |
| homeostatic | 9dpa | 54.95777437 | 22.67917909 | 38.81847673 | -1.276796768 |
| homeostatic | 9dpa | 30.59964599 | 26.95960549 | 28.77962574 | -0.194925601 |
| homeostatic | 9dpa | 29.1970477 | 26.1688397 | 27.6829437 | -0.155874233 |
| homeostatic | 9dpa | 428.4329166 | 469.732259 | 449.0825878 | 0.131640083 |
| homeostatic | 9dpa | 90.2612004 | 79.34005463 | 84.80062751 | -0.181569095 |
| homeostatic | 9dpa | 2643.866443 | 2742.165666 | 2693.016054 | 0.052010962 |
| homeostatic | 9dpa | 223.7664562 | 213.4886069 | 218.6275315 | -0.068461877 |
| homeostatic | 9dpa | 59.54420014 | 66.62339642 | 63.08379828 | 0.172507529 |
| homeostatic | 9dpa | 152.2445498 | 162.7208065 | 157.4826782 | 0.097548836 |
| homeostatic | 9dpa | 36.4088722 | 22.92099835 | 29.66493528 | -0.666879857 |
| homeostatic | 9dpa | 108.7216491 | 129.7399799 | 119.2308145 | 0.258434438 |
| homeostatic | 9dpa | 46.59439843 | 49.83668819 | 48.21554331 | 0.099676523 |
| homeostatic | 9dpa | 20.39945152 | 26.71801747 | 23.55873449 | 0.391735845 |
| homeostatic | 9dpa | 226.9550211 | 166.2817 | 196.6183605 | -0.448532907 |
| homeostatic | 9dpa | 362.4015603 | 341.4164144 | 351.9089873 | -0.085487801 |
| homeostatic | 9dpa | 146.2451248 | 120.1529586 | 133.1990417 | -0.282381622 |
| homeostatic | 9dpa | 604.2216955 | 543.4063401 | 573.8140178 | -0.154412528 |
| homeostatic | 9dpa | 461.1523931 | 410.6992914 | 435.9258422 | -0.168077052 |
| homeostatic | 9dpa | 65.0703025 | 62.1293097 | 63.5998061 | -0.079308766 |
| homeostatic | 9dpa | 258.5457666 | 242.9893945 | 250.7675805 | -0.093097047 |
| homeostatic | 9dpa | 28.07104948 | 18.30022828 | 23.18563888 | -0.617332447 |
| homeostatic | 9dpa | 16.08172268 | 22.64888253 | 19.3653026 | 0.490372847 |
| homeostatic | 9dpa | 238.978016 | 283.6002929 | 261.2891544 | 0.247558919 |
| homeostatic | 9dpa | 25.39431612 | 20.42374962 | 22.90903287 | -0.305400681 |
| homeostatic | 9dpa | 81.31580335 | 64.57548958 | 72.94564646 | -0.335944996 |
| homeostatic | 9dpa | 110.5785535 | 115.2919181 | 112.9352358 | 0.055803723 |
| homeostatic | 9dpa | 40.9748791 | 36.5624089 | 38.768644 | -0.176149446 |
| homeostatic | 9dpa | 39.10489931 | 43.26923114 | 41.18706523 | 0.144294813 |
| homeostatic | 9dpa | 92.36108972 | 51.58011335 | 71.97060153 | -0.84057461 |
| homeostatic | 9dpa | 175.3089879 | 149.0438619 | 162.1764249 | -0.233368907 |
| homeostatic | 9dpa | 261.5656383 | 272.8784994 | 267.2220689 | 0.054670169 |
| homeostatic | 9dpa | 75.56205671 | 102.8759207 | 89.21898873 | 0.445429663 |
| homeostatic | 9dpa | 148.5100496 | 135.9655211 | 142.2377854 | -0.130255816 |
| homeostatic | 9dpa | 40.8399421 | 37.818007 | 39.32897455 | -0.127930785 |
| homeostatic | 9dpa | 103.9865496 | 109.1008717 | 106.5437107 | 0.078846725 |
| homeostatic | 9dpa | 4489.331752 | 4299.990082 | 4394.660917 | -0.061845819 |
| homeostatic | 9dpa | 40.02185881 | 34.00984278 | 37.0158508 | -0.236009171 |
| homeostatic | 9dpa | 51.34507979 | 55.51520252 | 53.43014116 | 0.100350449 |
| homeostatic | 9dpa | 51.29429828 | 81.62524066 | 66.45976947 | 0.66901786 |
| homeostatic | 9dpa | 5465.858399 | 5377.201958 | 5421.530178 | -0.023310491 |
| homeostatic | 9dpa | 57.53394315 | 36.63449486 | 47.084219 | -0.65152315 |
| homeostatic | 9dpa | 22.16336672 | 38.70615715 | 30.43476193 | 0.80485727 |
| homeostatic | 9dpa | 104.0899764 | 92.05180028 | 98.07088833 | -0.173875034 |
| homeostatic | 9dpa | 2734.947046 | 2785.540605 | 2760.243825 | 0.026572639 |

| | | | | | |
|---|---|---|---|---|---|
| homeostatic | 9dpa | 92.63278182 | 58.4695058 | 75.55114381 | -0.664755155 |
| homeostatic | 9dpa | 35.01802227 | 39.91167441 | 37.46484834 | 0.179668793 |
| homeostatic | 9dpa | 22.19994889 | 10.45942083 | 16.32968486 | -1.086183137 |
| homeostatic | 9dpa | 99.05986689 | 119.8682942 | 109.4640805 | 0.272119376 |
| homeostatic | 9dpa | 23.6648103 | 32.68320548 | 28.17400789 | 0.46395475 |
| homeostatic | 9dpa | 479.5092743 | 496.0208041 | 487.7650392 | 0.047828688 |
| homeostatic | 9dpa | 680.6272803 | 604.2207522 | 642.4240162 | -0.171874946 |
| homeostatic | 9dpa | 45.28111392 | 34.42927883 | 39.85519638 | -0.395614182 |
| homeostatic | 9dpa | 117.9672673 | 106.8119196 | 112.3895935 | -0.14678608 |
| homeostatic | 9dpa | 48.09148426 | 31.16118057 | 39.62633241 | -0.628190934 |
| homeostatic | 9dpa | 21.68396081 | 38.40873773 | 30.04634927 | 0.825009941 |
| homeostatic | 9dpa | 5162.714999 | 5396.987939 | 5279.851469 | 0.064150382 |
| homeostatic | 9dpa | 28.600924 | 13.70568692 | 21.15330546 | -1.061899126 |
| homeostatic | 9dpa | 82.0727637 | 75.79055066 | 78.93165718 | -0.106588517 |
| homeostatic | 9dpa | 25.59267344 | 53.24293119 | 39.41780231 | 1.055924511 |
| homeostatic | 9dpa | 49.91317643 | 54.3530269 | 52.13310167 | 0.126356567 |
| homeostatic | 9dpa | 118.1402478 | 109.8386468 | 113.9894473 | -0.10473636 |
| homeostatic | 9dpa | 45.33762389 | 52.39163016 | 48.86462703 | 0.208554649 |
| homeostatic | 9dpa | 197.9900556 | 168.286779 | 183.1384173 | -0.236283076 |
| homeostatic | 9dpa | 29.88059331 | 61.68537806 | 45.78298568 | 1.045454465 |
| homeostatic | 9dpa | 111.6893725 | 82.51506214 | 97.10221731 | -0.43707428 |
| homeostatic | 9dpa | 83.81469066 | 40.69729278 | 62.25599172 | -1.041349789 |
| homeostatic | 9dpa | 27.25015338 | 42.53991509 | 34.89503424 | 0.641899037 |
| homeostatic | 9dpa | 245.0292351 | 285.3294736 | 265.1793543 | 0.218140355 |
| homeostatic | 9dpa | 722.3235094 | 702.6223027 | 712.472906 | -0.037859767 |
| homeostatic | 9dpa | 19.58019578 | 35.12105995 | 27.35062786 | 0.841854431 |
| homeostatic | 9dpa | 38.48841486 | 42.31739982 | 40.40290734 | 0.141121831 |
| homeostatic | 9dpa | 9.613756109 | 23.19922645 | 16.40649128 | 1.271856398 |
| homeostatic | 9dpa | 16.44042152 | 25.16002611 | 20.80022382 | 0.614919712 |
| homeostatic | 9dpa | 33.3771662 | 23.61745375 | 28.49730997 | -0.49961903 |
| homeostatic | 9dpa | 215.4200564 | 198.0219363 | 206.7209963 | -0.123461361 |
| homeostatic | 9dpa | 14.68513056 | 26.37238642 | 20.52875849 | 0.842654683 |
| homeostatic | 9dpa | 93.48730535 | 111.730028 | 102.6086667 | 0.256669292 |
| homeostatic | 9dpa | 14.18889896 | 34.20599027 | 24.19744462 | 1.270135564 |
| homeostatic | 9dpa | 32.90396934 | 25.80310406 | 29.3535367 | -0.355045981 |
| homeostatic | 9dpa | 31.00465364 | 15.02076993 | 23.01271178 | -1.043597141 |
| homeostatic | 9dpa | 52.27772144 | 47.43759472 | 49.85765808 | -0.140096042 |
| homeostatic | 9dpa | 55.77065329 | 47.97254043 | 51.87159686 | -0.210657967 |
| homeostatic | 9dpa | 56.56181662 | 91.35212005 | 73.95696834 | 0.690721508 |
| homeostatic | 9dpa | 119.3757196 | 246.8823111 | 183.1290153 | 1.048203296 |
| homeostatic | 9dpa | 26.10861684 | 34.52423327 | 30.31642506 | 0.400143723 |
| homeostatic | 9dpa | 247.0053534 | 284.1225508 | 265.5639521 | 0.200407136 |
| homeostatic | 9dpa | 55.91406145 | 40.8025488 | 48.35830512 | -0.449037698 |
| homeostatic | 9dpa | 97.30531511 | 109.6064683 | 103.4558917 | 0.173578613 |
| homeostatic | 9dpa | 52.4989364 | 33.15668971 | 42.82781306 | -0.65993045 |

| | | | | | |
|---|---|---|---|---|---|
| homeostatic | 9dpa | 28.45520067 | 23.31092973 | 25.8830652 | -0.277301757 |
| homeostatic | 9dpa | 97.74094952 | 103.2966767 | 100.5188131 | 0.076455738 |
| homeostatic | 9dpa | 36.69198529 | 64.95276257 | 50.82237393 | 0.82436482 |
| homeostatic | 9dpa | 294.100632 | 276.3475698 | 285.2241009 | -0.088686401 |
| homeostatic | 9dpa | 258.131061 | 270.9682687 | 264.5496649 | 0.070528166 |
| homeostatic | 9dpa | 379.3706539 | 442.4272203 | 410.8989371 | 0.22222411 |
| homeostatic | 9dpa | 98.35868908 | 55.22087912 | 76.7897841 | -0.832742853 |
| homeostatic | 9dpa | 31.85083652 | 26.18009457 | 29.01546555 | -0.288685501 |
| homeostatic | 9dpa | 42.1618792 | 24.27111506 | 33.21649713 | -0.795030247 |
| homeostatic | 9dpa | 31.33000047 | 41.02921632 | 36.17960839 | 0.391468723 |
| homeostatic | 9dpa | 33.9390097 | 46.31437381 | 40.12669176 | 0.448874025 |
| homeostatic | 9dpa | 31.47868343 | 23.33955877 | 27.4091211 | -0.425156961 |
| homeostatic | 9dpa | 9.470965344 | 20.70955561 | 15.09026048 | 1.125118735 |
| homeostatic | 9dpa | 198.2729332 | 179.6442358 | 188.9585845 | -0.137412821 |
| homeostatic | 9dpa | 55.91748699 | 31.28509649 | 43.60129174 | -0.838231318 |
| homeostatic | 9dpa | 210.3110311 | 201.475141 | 205.8930861 | -0.063723903 |
| homeostatic | 9dpa | 38.40778306 | 27.845988 | 33.12688553 | -0.464058609 |
| homeostatic | 9dpa | 73.26189147 | 65.19941494 | 69.2306532 | -0.177481308 |
| homeostatic | 9dpa | 49.15521848 | 42.98614039 | 46.07067944 | -0.188787407 |
| homeostatic | 9dpa | 2224.304035 | 2160.471129 | 2192.387582 | -0.041093108 |
| homeostatic | 9dpa | 169.6415094 | 158.3797118 | 164.0106106 | -0.097003619 |
| homeostatic | 9dpa | 37.75695423 | 42.17626107 | 39.96660765 | 0.171981096 |
| homeostatic | 9dpa | 55.47667095 | 51.52195785 | 53.4993144 | -0.098850328 |
| homeostatic | 9dpa | 40.96932772 | 73.51560776 | 57.24246774 | 0.843248563 |
| homeostatic | 9dpa | 34.998094 | 62.69684884 | 48.84747142 | 0.840771395 |
| homeostatic | 9dpa | 4797.218838 | 4920.870396 | 4859.044617 | 0.036454304 |
| homeostatic | 9dpa | 11.65771489 | 20.4630803 | 16.0603976 | 0.81457667 |
| homeostatic | 9dpa | 116.7699721 | 84.90918541 | 100.8395788 | -0.460572495 |
| homeostatic | 9dpa | 230.1515819 | 334.5874957 | 282.3695388 | 0.539367702 |
| homeostatic | 9dpa | 50.38787313 | 55.27851408 | 52.83319361 | 0.13104291 |
| homeostatic | 9dpa | 34.16576428 | 59.78252189 | 46.97414308 | 0.808265188 |
| homeostatic | 9dpa | 493.0502616 | 454.7044574 | 473.8773595 | -0.116262937 |
| homeostatic | 9dpa | 89.93171237 | 50.79325567 | 70.36248402 | -0.824494624 |
| homeostatic | 9dpa | 179.515185 | 131.4076428 | 155.4614139 | -0.449587529 |
| homeostatic | 9dpa | 1853.310656 | 1755.206515 | 1804.258586 | -0.077543209 |
| homeostatic | 9dpa | 71.13755088 | 62.59116411 | 66.86435749 | -0.185545517 |
| homeostatic | 9dpa | 88.46152706 | 79.72438084 | 84.09295395 | -0.141557658 |
| homeostatic | 9dpa | 72.89269237 | 65.09085365 | 68.99177301 | -0.159225135 |
| homeostatic | 9dpa | 14.50075551 | 30.08424045 | 22.29249798 | 1.054502562 |
| homeostatic | 9dpa | 44.51311121 | 31.97610505 | 38.24460813 | -0.475911562 |
| homeostatic | 9dpa | 34.28312667 | 46.67413666 | 40.47863167 | 0.445287133 |
| homeostatic | 9dpa | 45.50921402 | 50.49442936 | 48.00182169 | 0.132823324 |
| homeostatic | 9dpa | 819.3316796 | 724.2602362 | 771.7959579 | -0.177104194 |
| homeostatic | 9dpa | 650.1214843 | 635.8342499 | 642.9778671 | -0.032721808 |
| homeostatic | 9dpa | 70.80277704 | 84.82592733 | 77.81435218 | 0.259233678 |

| | | | | | |
|---|---|---|---|---|---|
| homeostatic | 9dpa | 252.7716376 | 234.524896 | 243.6482668 | -0.104880666 |
| homeostatic | 9dpa | 523.930919 | 539.5264024 | 531.7286607 | 0.046463518 |
| homeostatic | 9dpa | 118.2896138 | 110.3550609 | 114.3223374 | -0.093168621 |
| homeostatic | 9dpa | 43.60550183 | 35.94555501 | 39.77552842 | -0.285809862 |
| homeostatic | 9dpa | 16.81162784 | 26.02864811 | 21.42013798 | 0.632410109 |
| homeostatic | 9dpa | 97.99862416 | 116.6063374 | 107.3024808 | 0.248235796 |
| homeostatic | 9dpa | 39.74375343 | 45.11139127 | 42.42757235 | 0.190536641 |
| homeostatic | 9dpa | 47.5455241 | 19.86388352 | 33.70470381 | -1.260848235 |
| homeostatic | 9dpa | 45.68036088 | 19.03419143 | 32.35727616 | -1.260936465 |
| homeostatic | 9dpa | 278.6333602 | 240.9860276 | 259.8096939 | -0.208985265 |
| homeostatic | 9dpa | 261.2201034 | 232.9249911 | 247.0725472 | -0.167423587 |
| homeostatic | 9dpa | 26.06827771 | 29.56697123 | 27.81762447 | 0.195314613 |
| homeostatic | 9dpa | 55.48031256 | 50.71048067 | 53.09539662 | -0.13094099 |
| homeostatic | 9dpa | 608.6799454 | 622.4917848 | 615.5858651 | 0.035126401 |
| homeostatic | 9dpa | 218.3438105 | 249.4206996 | 233.8822551 | 0.191697406 |
| homeostatic | 9dpa | 47.28928681 | 113.1492937 | 80.21929026 | 1.258409003 |
| homeostatic | 9dpa | 51.90876706 | 79.63874417 | 65.77375562 | 0.617273012 |
| homeostatic | 9dpa | 1208.406086 | 1148.332842 | 1178.369464 | -0.074055271 |
| homeostatic | 9dpa | 33.49500482 | 37.97745073 | 35.73622777 | 0.17557753 |
| homeostatic | 9dpa | 20.77121788 | 32.32008675 | 26.54565232 | 0.634449855 |
| homeostatic | 9dpa | 35.76406856 | 30.72352897 | 33.24379876 | -0.216005789 |
| homeostatic | 9dpa | 52.92142522 | 60.85388726 | 56.88765624 | 0.206347751 |
| homeostatic | 9dpa | 18.45344841 | 28.72023583 | 23.58684212 | 0.63688284 |
| homeostatic | 9dpa | 79.68460813 | 50.8879655 | 65.28628681 | -0.646906381 |
| homeostatic | 9dpa | 20.38387768 | 35.16946332 | 27.7766705 | 0.78595622 |
| homeostatic | 9dpa | 15.63031086 | 24.28348473 | 19.9568978 | 0.639305933 |
| homeostatic | 9dpa | 84.19654971 | 54.68532981 | 69.44093976 | -0.623606906 |
| homeostatic | 9dpa | 81.05821771 | 94.50096947 | 87.77959359 | 0.219094361 |
| homeostatic | 9dpa | 41.22159739 | 36.39999405 | 38.81079572 | -0.166295525 |
| homeostatic | 9dpa | 34.08375927 | 70.3299428 | 52.20685103 | 1.044746461 |
| homeostatic | 9dpa | 32.76967599 | 29.42025179 | 31.09496389 | -0.144812552 |
| homeostatic | 9dpa | 62.98059568 | 30.83613839 | 46.90836703 | -1.030295163 |
| homeostatic | 9dpa | 186.2454578 | 170.4570638 | 178.3512608 | -0.125905618 |
| homeostatic | 9dpa | 28.63402717 | 15.94387078 | 22.28894898 | -0.84515734 |
| homeostatic | 9dpa | 10.53870442 | 25.21898749 | 17.87884596 | 1.259815028 |
| homeostatic | 9dpa | 3776.958573 | 3685.171651 | 3731.065112 | -0.03530838 |
| homeostatic | 9dpa | 31.56639583 | 43.88114362 | 37.72376972 | 0.477097142 |
| homeostatic | 9dpa | 17.34263735 | 26.53826705 | 21.9404522 | 0.609136445 |
| homeostatic | 9dpa | 436.2454679 | 455.8400903 | 446.0427791 | 0.066108775 |
| homeostatic | 9dpa | 502.5134928 | 532.1572943 | 517.3353935 | 0.079943579 |
| homeostatic | 9dpa | 246.0332059 | 254.3438376 | 250.1885217 | 0.053098274 |
| homeostatic | 9dpa | 406.0798281 | 388.4160208 | 397.2479245 | -0.063644467 |
| homeostatic | 9dpa | 68.04654962 | 55.11973729 | 61.58314346 | -0.305355948 |
| homeostatic | 9dpa | 62.07987895 | 46.48721698 | 54.28354797 | -0.415138113 |
| homeostatic | 9dpa | 24.20982769 | 11.67521479 | 17.94252124 | -1.053258054 |

| | | | | | |
|---|---|---|---|---|---|
| homeostatic | 9dpa | 24.20982769 | 11.67521479 | 17.94252124 | -1.053258054 |
| homeostatic | 9dpa | 56.41638877 | 49.68633605 | 53.05136241 | -0.182541589 |
| homeostatic | 9dpa | 35.91516246 | 23.50633414 | 29.7107483 | -0.611114325 |
| homeostatic | 9dpa | 27.54858319 | 22.70571375 | 25.12714847 | -0.289309815 |
| homeostatic | 9dpa | 25.40820149 | 12.15556075 | 18.78188112 | -1.064927632 |
| homeostatic | 9dpa | 103.1807979 | 90.80829333 | 96.99454563 | -0.188541926 |
| homeostatic | 9dpa | 39.39433965 | 36.27464956 | 37.8344946 | -0.107107282 |
| homeostatic | 9dpa | 15.10844472 | 31.12866264 | 23.11855368 | 1.040308602 |
| homeostatic | 9dpa | 49.45833407 | 31.94713975 | 40.70273691 | -0.631071699 |
| homeostatic | 9dpa | 43.11871862 | 53.01383464 | 48.06627663 | 0.292323842 |
| homeostatic | 9dpa | 87.94001173 | 70.22653813 | 79.08327493 | -0.3236447 |
| homeostatic | 9dpa | 47.60682163 | 35.36289556 | 41.4848586 | -0.427733892 |
| homeostatic | 9dpa | 35.11055526 | 30.29274614 | 32.7016507 | -0.220766516 |
| homeostatic | 9dpa | 26.73007837 | 15.43482728 | 21.08245282 | -0.78878586 |
| homeostatic | 9dpa | 57.35740132 | 42.13598647 | 49.7466939 | -0.444381927 |
| homeostatic | 9dpa | 262.0674502 | 274.3853448 | 268.2263975 | 0.066657912 |
| homeostatic | 9dpa | 19123.06202 | 20083.89362 | 19603.47782 | 0.070775108 |
| homeostatic | 9dpa | 440.3372763 | 474.0428379 | 457.1900571 | 0.106551478 |
| homeostatic | 9dpa | 28.80413759 | 43.48316672 | 36.14365215 | 0.592264258 |
| homeostatic | 9dpa | 84.97008657 | 91.16376345 | 88.06692501 | 0.094994542 |
| homeostatic | 9dpa | 86.80237808 | 65.49452986 | 76.14845397 | -0.404752657 |
| homeostatic | 9dpa | 57.9228865 | 64.46227441 | 61.19258046 | 0.156883447 |
| homeostatic | 9dpa | 650.8461236 | 622.5720198 | 636.7090717 | -0.064313634 |
| homeostatic | 9dpa | 38.25016184 | 43.24062769 | 40.74539477 | 0.183879306 |
| homeostatic | 9dpa | 247.9756676 | 221.796272 | 234.8859698 | -0.158882022 |
| homeostatic | 9dpa | 37.7684877 | 77.4975202 | 57.63300395 | 1.037801501 |
| homeostatic | 9dpa | 134.4152396 | 117.1514495 | 125.7833446 | -0.19799665 |
| homeostatic | 9dpa | 3172.991078 | 3089.029227 | 3131.010153 | -0.037653352 |
| homeostatic | 9dpa | 53.95065311 | 62.23023945 | 58.09044628 | 0.206100162 |
| homeostatic | 9dpa | 21.85932689 | 28.79639786 | 25.32786238 | 0.395995761 |
| homeostatic | 9dpa | 5117.167873 | 5274.530775 | 5195.849324 | 0.043545168 |
| homeostatic | 9dpa | 70.40713723 | 63.62438772 | 67.01576248 | -0.146759551 |
| homeostatic | 9dpa | 43.97825615 | 69.18159578 | 56.57992597 | 0.654151784 |
| homeostatic | 9dpa | 25.50725007 | 35.263962 | 30.38560603 | 0.4656641 |
| homeostatic | 9dpa | 103.2596442 | 88.77308783 | 96.01636602 | -0.217427959 |
| homeostatic | 9dpa | 24.91816863 | 19.48608729 | 22.20212796 | -0.37012141 |
| homeostatic | 9dpa | 11.93744921 | 20.76103232 | 16.34924076 | 0.800259765 |
| homeostatic | 9dpa | 998.4285259 | 1034.165668 | 1016.297097 | 0.052705633 |
| homeostatic | 9dpa | 40.43423893 | 35.77050524 | 38.10237209 | -0.176231487 |
| homeostatic | 9dpa | 91.30095421 | 110.7488343 | 101.0248942 | 0.276641092 |
| homeostatic | 9dpa | 291.591405 | 301.2803719 | 296.4358884 | 0.044348525 |
| homeostatic | 9dpa | 43.68768782 | 28.61127298 | 36.1494804 | -0.61178283 |
| homeostatic | 9dpa | 27.70882541 | 18.02523301 | 22.86702921 | -0.622333535 |
| homeostatic | 9dpa | 26.02627568 | 53.03639662 | 39.53133615 | 1.028064011 |
| homeostatic | 9dpa | 128.7006077 | 154.816891 | 141.7587494 | 0.264534081 |

| | | | | | |
|---|---|---|---|---|---|
| homeostatic | 9dpa | 30.76116439 | 28.16041768 | 29.46079103 | -0.119533444 |
| homeostatic | 9dpa | 442.6660095 | 501.6759802 | 472.1709948 | 0.180248875 |
| homeostatic | 9dpa | 36.91229767 | 32.50597589 | 34.70913678 | -0.177532105 |
| homeostatic | 9dpa | 32.24464969 | 57.58620904 | 44.91542937 | 0.836902996 |
| homeostatic | 9dpa | 44.63893599 | 25.43227109 | 35.03560354 | -0.813853904 |
| homeostatic | 9dpa | 307.4115921 | 324.2955641 | 315.8535781 | 0.074999476 |
| homeostatic | 9dpa | 134.7520373 | 56.69794773 | 95.72499251 | -1.248869091 |
| homeostatic | 9dpa | 5797.594562 | 5636.705519 | 5717.150041 | -0.040107683 |
| homeostatic | 9dpa | 33.6451285 | 29.31103034 | 31.47807942 | -0.193428084 |
| homeostatic | 9dpa | 25.61899697 | 52.20215134 | 38.91057416 | 1.027715064 |
| homeostatic | 9dpa | 23.63528522 | 40.91603416 | 32.27565969 | 0.791803813 |
| homeostatic | 9dpa | 69.11664633 | 81.67481882 | 75.39573257 | 0.239760851 |
| homeostatic | 9dpa | 23.78323151 | 42.78589147 | 33.28456149 | 0.844802581 |
| homeostatic | 9dpa | 1382.549883 | 1416.375674 | 1399.462779 | 0.036068241 |
| homeostatic | 9dpa | 233.3264569 | 215.6567863 | 224.4916216 | -0.117762066 |
| homeostatic | 9dpa | 84.96725887 | 62.08024394 | 73.5237514 | -0.452258307 |
| homeostatic | 9dpa | 100.3113666 | 139.5950797 | 119.9532232 | 0.477819452 |
| homeostatic | 9dpa | 316.5605703 | 297.9114622 | 307.2360163 | -0.086191367 |
| homeostatic | 9dpa | 311.3479614 | 342.357344 | 326.8526527 | 0.13486232 |
| homeostatic | 9dpa | 118.5152694 | 206.2489586 | 162.382114 | 0.79873941 |
| homeostatic | 9dpa | 17.9464448 | 28.58346037 | 23.26495258 | 0.668060903 |
| homeostatic | 9dpa | 12862.8075 | 12501.47373 | 12682.14062 | -0.041031337 |
| homeostatic | 9dpa | 121.0926671 | 140.5525372 | 130.8226022 | 0.21367872 |
| homeostatic | 9dpa | 25.41178394 | 33.95677853 | 29.68428123 | 0.417526888 |
| homeostatic | 9dpa | 95.70658931 | 102.0487173 | 98.87765331 | 0.090118107 |
| homeostatic | 9dpa | 88.39798672 | 110.8787805 | 99.63838363 | 0.324798408 |
| homeostatic | 9dpa | 63.19940372 | 68.58295072 | 65.89117722 | 0.112411733 |
| homeostatic | 9dpa | 151.9961553 | 172.05223 | 162.0241927 | 0.176819188 |
| homeostatic | 9dpa | 52.64605583 | 58.48923341 | 55.56764462 | 0.148722623 |
| homeostatic | 9dpa | 52.64605583 | 58.48923341 | 55.56764462 | 0.148722623 |
| homeostatic | 9dpa | 52.64605583 | 58.48923341 | 55.56764462 | 0.148722623 |
| homeostatic | 9dpa | 52.64605583 | 58.48923341 | 55.56764462 | 0.148722623 |
| homeostatic | 9dpa | 27.61675469 | 13.46576259 | 20.54125864 | -1.036339607 |
| homeostatic | 9dpa | 9.019966995 | 21.47125255 | 15.24560977 | 1.250137815 |
| homeostatic | 9dpa | 324.4110919 | 291.5135613 | 307.9623266 | -0.152839396 |
| homeostatic | 9dpa | 1108.674393 | 1155.026003 | 1131.850198 | 0.061217286 |
| homeostatic | 9dpa | 303.7912197 | 284.7477658 | 294.2694927 | -0.095796798 |
| homeostatic | 9dpa | 91.94541063 | 87.54388012 | 89.74464537 | -0.074826008 |
| homeostatic | 9dpa | 81.62169287 | 75.43379146 | 78.52774217 | -0.106397935 |
| homeostatic | 9dpa | 185.3471089 | 168.6842388 | 177.0156738 | -0.135813024 |
| homeostatic | 9dpa | 165.8085912 | 143.2990337 | 154.5538124 | -0.207634404 |
| homeostatic | 9dpa | 415.1106558 | 387.6555439 | 401.3830999 | -0.100358938 |
| homeostatic | 9dpa | 209.3612409 | 172.4814807 | 190.9213608 | -0.279864116 |
| homeostatic | 9dpa | 71.76896962 | 63.38185477 | 67.57541219 | -0.174947703 |
| homeostatic | 9dpa | 38.08271411 | 31.27781185 | 34.68026298 | -0.282424385 |

| | | | | | |
|---|---|---|---|---|---|
| homeostatic | 9dpa | 116.9187441 | 132.8220136 | 124.8703789 | 0.182148835 |
| homeostatic | 9dpa | 27.6517164 | 23.32430924 | 25.48801282 | -0.237304265 |
| homeostatic | 9dpa | 335.9328791 | 350.2543669 | 343.093623 | 0.062721705 |
| homeostatic | 9dpa | 196.2540623 | 207.7905352 | 202.0222988 | 0.085262088 |
| homeostatic | 9dpa | 56.73449077 | 31.79931168 | 44.26690123 | -0.834577521 |
| homeostatic | 9dpa | 38.4561777 | 32.34562912 | 35.40090341 | -0.250184251 |
| homeostatic | 9dpa | 54.45927466 | 39.87075971 | 47.16501719 | -0.451757412 |
| homeostatic | 9dpa | 503.8133388 | 474.8718209 | 489.3425799 | -0.085824262 |
| homeostatic | 9dpa | 320.7046395 | 290.6192516 | 305.6619455 | -0.141959123 |
| homeostatic | 9dpa | 54.23074338 | 95.29774145 | 74.76424241 | 0.813846919 |
| homeostatic | 9dpa | 33.60272402 | 30.53165458 | 32.0671893 | -0.157429756 |
| homeostatic | 9dpa | 94.06240918 | 84.70075882 | 89.381584 | -0.150844729 |
| homeostatic | 9dpa | 34.47280047 | 30.22350452 | 32.3481525 | -0.206324859 |
| homeostatic | 9dpa | 27.76811776 | 42.33257154 | 35.05034465 | 0.60680724 |
| homeostatic | 9dpa | 90.32297563 | 44.19537037 | 67.259173 | -1.031012561 |
| homeostatic | 9dpa | 46.6928465 | 62.29658578 | 54.49471614 | 0.41699591 |
| homeostatic | 9dpa | 344.5418862 | 313.5260973 | 329.0339918 | -0.138238304 |
| homeostatic | 9dpa | 70.90182961 | 66.08844166 | 68.49513564 | -0.11280993 |
| homeostatic | 9dpa | 160.0673997 | 184.1502095 | 172.1088046 | 0.202993473 |
| homeostatic | 9dpa | 27.84458645 | 23.32559478 | 25.58509061 | -0.248247685 |
| homeostatic | 9dpa | 45.73330202 | 56.30556235 | 51.01943218 | 0.293765849 |
| homeostatic | 9dpa | 30.19111036 | 19.97619871 | 25.08365453 | -0.597631696 |
| homeostatic | 9dpa | 74.94182475 | 36.47014171 | 55.70598323 | -1.039642524 |
| homeostatic | 9dpa | 210.7241044 | 171.0950096 | 190.909557 | -0.299838429 |
| homeostatic | 9dpa | 50.97085803 | 38.09902895 | 44.53494349 | -0.422143052 |
| homeostatic | 9dpa | 50.97085803 | 38.09902895 | 44.53494349 | -0.422143052 |
| homeostatic | 9dpa | 22.01957724 | 16.83338285 | 19.42648005 | -0.388193154 |
| homeostatic | 9dpa | 9041.940515 | 8744.236115 | 8893.088315 | -0.048357518 |
| homeostatic | 9dpa | 21.65750264 | 33.73391887 | 27.69571076 | 0.638157291 |
| homeostatic | 9dpa | 149.78816 | 166.911727 | 158.3499435 | 0.156175535 |
| homeostatic | 9dpa | 134.8950659 | 125.2576153 | 130.0763406 | -0.111544769 |
| homeostatic | 9dpa | 186.4433134 | 171.7118579 | 179.0775857 | -0.121318703 |
| homeostatic | 9dpa | 111.4648385 | 80.99290547 | 96.22887197 | -0.458347053 |
| homeostatic | 9dpa | 28.3093211 | 31.99905749 | 30.1541893 | 0.187091455 |
| homeostatic | 9dpa | 358.3689039 | 330.5836006 | 344.4762523 | -0.117892247 |
| homeostatic | 9dpa | 34.05155303 | 25.85933056 | 29.95544179 | -0.403862935 |
| homeostatic | 9dpa | 167.0733437 | 176.8559734 | 171.9646586 | 0.085548424 |
| homeostatic | 9dpa | 1689.672092 | 1815.04538 | 1752.358736 | 0.103831554 |
| homeostatic | 9dpa | 2448.859362 | 2349.712695 | 2399.286029 | -0.058945836 |
| homeostatic | 9dpa | 416.0424786 | 405.7526013 | 410.8975399 | -0.029171915 |
| homeostatic | 9dpa | 25.80711737 | 32.68142257 | 29.24426997 | 0.332371004 |
| homeostatic | 9dpa | 286.7058681 | 271.2628532 | 278.9843606 | -0.08279548 |
| homeostatic | 9dpa | 12.40245462 | 29.35600566 | 20.87923014 | 1.242233608 |
| homeostatic | 9dpa | 9.839967056 | 17.54714169 | 13.69355438 | 0.834234297 |
| homeostatic | 9dpa | 48.31676179 | 40.83785963 | 44.57731071 | -0.230629157 |

| | | | | | |
|---|---|---|---|---|---|
| homeostatic | 9dpa | 159.2602412 | 223.0741639 | 191.1672025 | 0.485437545 |
| homeostatic | 9dpa | 91.62756321 | 96.97773258 | 94.30264789 | 0.089438988 |
| homeostatic | 9dpa | 19.43979388 | 29.40875562 | 24.42427475 | 0.594218477 |
| homeostatic | 9dpa | 35.41012283 | 20.33617362 | 27.87314822 | -0.800340211 |
| homeostatic | 9dpa | 64.17831781 | 27.17299887 | 45.67565834 | -1.238993458 |
| homeostatic | 9dpa | 67.51271626 | 102.8162261 | 85.16447116 | 0.60746772 |
| homeostatic | 9dpa | 82.2701525 | 70.14238024 | 76.20626637 | -0.223363004 |
| homeostatic | 9dpa | 25.63193708 | 16.57901494 | 21.10547601 | -0.630457008 |
| homeostatic | 9dpa | 695.0217929 | 729.2969266 | 712.1593598 | 0.071451471 |
| homeostatic | 9dpa | 54.79369168 | 59.03654014 | 56.91511591 | 0.116017349 |
| homeostatic | 9dpa | 618.0518211 | 589.8767719 | 603.9642965 | -0.065819707 |
| homeostatic | 9dpa | 53.38688124 | 57.1060673 | 55.24647427 | 0.090543599 |
| homeostatic | 9dpa | 3174.009535 | 3267.360457 | 3220.684996 | 0.041869164 |
| homeostatic | 9dpa | 30.82520775 | 34.24602328 | 32.53561551 | 0.141775238 |
| homeostatic | 9dpa | 49.92017885 | 117.618847 | 83.76951295 | 1.236516052 |
| homeostatic | 9dpa | 71.52460912 | 66.44314806 | 68.98387859 | -0.099306589 |
| homeostatic | 9dpa | 52.82976308 | 44.75397758 | 48.79187033 | -0.247742808 |
| homeostatic | 9dpa | 12.81868972 | 22.11677044 | 17.46773008 | 0.788996647 |
| homeostatic | 9dpa | 140.8882109 | 158.1504969 | 149.5193539 | 0.166536356 |
| homeostatic | 9dpa | 32.02088283 | 75.48529371 | 53.75308827 | 1.236620983 |
| homeostatic | 9dpa | 33.45884988 | 68.27601094 | 50.86743041 | 1.029057418 |
| homeostatic | 9dpa | 1013.963125 | 977.8804501 | 995.9217873 | -0.053664177 |
| homeostatic | 9dpa | 49.82417191 | 59.64951057 | 54.73684124 | 0.257883524 |
| homeostatic | 9dpa | 166.3958274 | 180.7059111 | 173.5508692 | 0.117682372 |
| homeostatic | 9dpa | 29.11311239 | 40.73807877 | 34.92559558 | 0.483992916 |
| homeostatic | 9dpa | 1425.759057 | 1583.755255 | 1504.757156 | 0.15208932 |
| homeostatic | 9dpa | 93260.5099 | 97679.26341 | 95469.88666 | 0.066790516 |
| homeostatic | 9dpa | 11.17274359 | 26.35941865 | 18.76608112 | 1.238413978 |
| homeostatic | 9dpa | 27.30210063 | 30.36149392 | 28.83179728 | 0.148108627 |
| homeostatic | 9dpa | 217.8199304 | 237.9188711 | 227.8694008 | 0.129671812 |
| homeostatic | 9dpa | 25.46268107 | 51.43773136 | 38.45020622 | 1.013785474 |
| homeostatic | 9dpa | 64.00561585 | 69.43541827 | 66.72051706 | 0.122897745 |
| homeostatic | 9dpa | 230.5179592 | 258.0632611 | 244.2906101 | 0.163598533 |
| homeostatic | 9dpa | 24.0478558 | 41.12428066 | 32.58606823 | 0.7743934 |
| homeostatic | 9dpa | 26.85220749 | 15.32111181 | 21.08665965 | -0.804242784 |
| homeostatic | 9dpa | 2638.481108 | 2563.727568 | 2601.104338 | -0.040440114 |
| homeostatic | 9dpa | 7714.222872 | 8073.470318 | 7893.846595 | 0.065583744 |
| homeostatic | 9dpa | 485.38396 | 532.2748986 | 508.8294293 | 0.132165045 |
| homeostatic | 9dpa | 38.70007223 | 54.06573393 | 46.38290308 | 0.481739375 |
| homeostatic | 9dpa | 232.9743855 | 223.0231751 | 227.9987803 | -0.057021455 |
| homeostatic | 9dpa | 88.11739955 | 62.70762462 | 75.41251208 | -0.488469557 |
| homeostatic | 9dpa | 17.52746342 | 41.24322285 | 29.38534314 | 1.235184297 |
| homeostatic | 9dpa | 22.25709641 | 44.90462283 | 33.58085962 | 1.012995858 |
| homeostatic | 9dpa | 31.86117895 | 38.79096686 | 35.3260729 | 0.272378549 |
| homeostatic | 9dpa | 44.72387301 | 47.14877901 | 45.93632601 | 0.086335527 |

| | | | | | |
|---|---|---|---|---|---|
| homeostatic | 9dpa | 19.47495936 | 45.79834864 | 32.636654 | 1.234249557 |
| homeostatic | 9dpa | 145.8190983 | 130.9057805 | 138.3624394 | -0.154090913 |
| homeostatic | 9dpa | 38.99525569 | 43.29977776 | 41.14751673 | 0.153446564 |
| homeostatic | 9dpa | 51.90460867 | 22.03959008 | 36.97209938 | -1.23370807 |
| homeostatic | 9dpa | 68.58669963 | 75.66773724 | 72.12721844 | 0.141133869 |
| homeostatic | 9dpa | 116.3303159 | 109.0121987 | 112.6712573 | -0.08101211 |
| homeostatic | 9dpa | 318.8247772 | 341.0243522 | 329.9245647 | 0.09792915 |
| homeostatic | 9dpa | 37.85572887 | 21.91885324 | 29.88729105 | -0.785680498 |
| homeostatic | 9dpa | 24.06958157 | 18.51244008 | 21.29101083 | -0.384920843 |
| homeostatic | 9dpa | 16.97103601 | 39.8940536 | 28.43254481 | 1.233765535 |
| homeostatic | 9dpa | 10.80580183 | 19.31093215 | 15.05836699 | 0.832688232 |
| homeostatic | 9dpa | 420.3112713 | 380.4932669 | 400.4022691 | -0.143613377 |
| homeostatic | 9dpa | 119.4158409 | 86.7919297 | 103.1038853 | -0.46126599 |
| homeostatic | 9dpa | 32.46251157 | 21.07934081 | 26.77092619 | -0.62072853 |
| homeostatic | 9dpa | 49.64948774 | 24.63654845 | 37.1430181 | -1.00971078 |
| homeostatic | 9dpa | 25.96325923 | 19.58059543 | 22.77192733 | -0.413215792 |
| homeostatic | 9dpa | 29.44403386 | 35.93630979 | 32.69017183 | 0.281044874 |
| homeostatic | 9dpa | 61.53732903 | 39.11144799 | 50.32438851 | -0.653180598 |
| homeostatic | 9dpa | 23.51059721 | 40.81986672 | 32.16523196 | 0.796705756 |
| homeostatic | 9dpa | 49.40596159 | 115.9725255 | 82.68924355 | 1.230899714 |
| homeostatic | 9dpa | 156.0270192 | 132.0100951 | 144.0185571 | -0.241107161 |
| homeostatic | 9dpa | 21.40440722 | 10.4061697 | 15.90528846 | -1.041756885 |
| homeostatic | 9dpa | 114.8002496 | 128.9614847 | 121.8808672 | 0.164947492 |
| homeostatic | 9dpa | 108.877988 | 114.0315107 | 111.4547493 | 0.058184674 |
| homeostatic | 9dpa | 276.167636 | 259.6116301 | 267.8896331 | -0.085165164 |
| homeostatic | 9dpa | 100.7485963 | 87.19952696 | 93.97406162 | -0.207091878 |
| homeostatic | 9dpa | 29.46526127 | 43.93155925 | 36.69841026 | 0.576978617 |
| homeostatic | 9dpa | 178.1852921 | 172.6035374 | 175.3944147 | -0.053030338 |
| homeostatic | 9dpa | 146.199078 | 154.3345498 | 150.2668139 | 0.083626605 |
| homeostatic | 9dpa | 42.58549644 | 48.03721913 | 45.31135778 | 0.16937722 |
| homeostatic | 9dpa | 40.05587438 | 46.61794994 | 43.33691216 | 0.214344097 |
| homeostatic | 9dpa | 161.6306171 | 180.5017229 | 171.06617 | 0.158404424 |
| homeostatic | 9dpa | 67.72155339 | 72.63795134 | 70.17975236 | 0.087663319 |
| homeostatic | 9dpa | 27.20269175 | 11.61273191 | 19.40771183 | -1.231733328 |
| homeostatic | 9dpa | 26.33549198 | 18.99777218 | 22.66663208 | -0.465777572 |
| homeostatic | 9dpa | 37.86267112 | 51.30011344 | 44.58139228 | 0.438146636 |
| homeostatic | 9dpa | 18924.72086 | 19491.8553 | 19208.28808 | 0.042697417 |
| homeostatic | 9dpa | 35.99796189 | 23.68171247 | 29.83983718 | -0.606803936 |
| homeostatic | 9dpa | 47.44137532 | 71.8348362 | 59.63810576 | 0.598961584 |
| homeostatic | 9dpa | 130.4075379 | 181.5888391 | 155.9981885 | 0.478178072 |
| homeostatic | 9dpa | 20.16597625 | 27.86106797 | 24.01352211 | 0.471533413 |
| homeostatic | 9dpa | 432.1868569 | 425.896604 | 429.0417304 | -0.026854024 |
| homeostatic | 9dpa | 24.32293301 | 16.37486183 | 20.34889742 | -0.57100742 |
| homeostatic | 9dpa | 24.32293301 | 16.37486183 | 20.34889742 | -0.57100742 |
| homeostatic | 9dpa | 24.32293301 | 16.37486183 | 20.34889742 | -0.57100742 |

| | | | | | |
| --- | --- | --- | --- | --- | --- |
| homeostatic | 9dpa | 24.32293301 | 16.37486183 | 20.34889742 | -0.57100742 |
| homeostatic | 9dpa | 17.58893564 | 35.45651154 | 26.52272359 | 1.010248178 |
| homeostatic | 9dpa | 23.89302815 | 35.5307489 | 29.71188852 | 0.572199078 |
| homeostatic | 9dpa | 78.69596728 | 70.28309348 | 74.48953038 | -0.157374214 |
| homeostatic | 9dpa | 899.7878908 | 879.76809 | 889.7779904 | -0.030682351 |
| homeostatic | 9dpa | 47.82130294 | 41.41403707 | 44.61767 | -0.219349138 |
| homeostatic | 9dpa | 39.46781808 | 68.93639846 | 54.20210827 | 0.803355645 |
| homeostatic | 9dpa | 326.3562671 | 334.7036743 | 330.5299707 | 0.038582905 |
| homeostatic | 9dpa | 696.7408749 | 674.6649342 | 685.7029046 | -0.046724461 |
| homeostatic | 9dpa | 105144.1163 | 110888.7297 | 108016.423 | 0.076747413 |
| homeostatic | 9dpa | 11.04945957 | 25.93894677 | 18.49420317 | 1.228558165 |
| homeostatic | 9dpa | 44.60287447 | 59.05225068 | 51.82756257 | 0.403678064 |
| homeostatic | 9dpa | 20.82473213 | 41.77911072 | 31.30192142 | 1.004055657 |
| homeostatic | 9dpa | 78.62946545 | 91.99667431 | 85.31306988 | 0.224887095 |
| homeostatic | 9dpa | 35.06445705 | 26.2756731 | 30.67006508 | -0.417034831 |
| homeostatic | 9dpa | 41.18186736 | 33.86601792 | 37.52394264 | -0.273366882 |
| homeostatic | 9dpa | 9.98403577 | 23.38638814 | 16.68521195 | 1.228011366 |
| homeostatic | 9dpa | 8.568968645 | 20.09466183 | 14.33181524 | 1.228519988 |
| homeostatic | 9dpa | 38.80789346 | 35.3082518 | 37.05807263 | -0.140490887 |
| homeostatic | 9dpa | 38.620264 | 44.28678171 | 41.45352285 | 0.193695778 |
| homeostatic | 9dpa | 63.58257028 | 88.80844183 | 76.19550605 | 0.482332265 |
| homeostatic | 9dpa | 22.65857423 | 31.21646765 | 26.93752094 | 0.46494093 |
| homeostatic | 9dpa | 122.7175778 | 132.7634669 | 127.7405223 | 0.105844255 |
| homeostatic | 9dpa | 26.66151055 | 15.4036215 | 21.03256602 | -0.78904122 |
| homeostatic | 9dpa | 65.74268526 | 69.95359848 | 67.84814187 | 0.098601145 |
| homeostatic | 9dpa | 70.56243726 | 34.80737185 | 52.68490456 | -1.018979261 |
| homeostatic | 9dpa | 25.72329337 | 60.10422439 | 42.91375888 | 1.224524495 |
| homeostatic | 9dpa | 50.62361165 | 55.97440476 | 53.2990082 | 0.156481412 |
| homeostatic | 9dpa | 35.33080595 | 17.632266 | 26.48153598 | -1.001451793 |
| homeostatic | 9dpa | 16.48487219 | 28.53241553 | 22.50864386 | 0.789642195 |
| homeostatic | 9dpa | 18.17985114 | 23.0932671 | 20.63655912 | 0.34510641 |
| homeostatic | 9dpa | 59.60174285 | 25.51407648 | 42.55790966 | -1.223900703 |
| homeostatic | 9dpa | 1689.941811 | 1636.824225 | 1663.383018 | -0.046429312 |
| homeostatic | 9dpa | 7.666971945 | 15.99414795 | 11.83055995 | 1.056064811 |
| homeostatic | 9dpa | 29.32803848 | 34.05630564 | 31.69217206 | 0.197240749 |
| homeostatic | 9dpa | 2540.535545 | 2658.510435 | 2599.52299 | 0.06520135 |
| homeostatic | 9dpa | 18.30406558 | 36.96270836 | 27.63338697 | 1.014053717 |
| homeostatic | 9dpa | 521.8806768 | 510.3874553 | 516.1340661 | -0.031140363 |
| homeostatic | 9dpa | 68.64202821 | 82.2906906 | 75.46635941 | 0.25930513 |
| homeostatic | 9dpa | 51.98639084 | 80.08935495 | 66.03787289 | 0.623791702 |
| homeostatic | 9dpa | 201.8065712 | 225.206545 | 213.5065581 | 0.157844209 |
| homeostatic | 9dpa | 12.94240491 | 26.54559044 | 19.74399768 | 1.035365098 |
| homeostatic | 9dpa | 24.46643314 | 32.02269022 | 28.24456168 | 0.392603801 |
| homeostatic | 9dpa | 299.0300042 | 257.4003697 | 278.2151869 | -0.216442979 |
| homeostatic | 9dpa | 28.72960662 | 49.26060115 | 38.99510388 | 0.778481566 |

| | | | | | |
| --- | --- | --- | --- | --- | --- |
| homeostatic | 9dpa | 82.76139601 | 110.3134285 | 96.53741224 | 0.415584311 |
| homeostatic | 9dpa | 14.29071854 | 33.36150628 | 23.82611241 | 1.223408502 |
| homeostatic | 9dpa | 512.7216337 | 499.1414372 | 505.9315355 | -0.04055897 |
| homeostatic | 9dpa | 172.9822804 | 183.40156 | 178.1919202 | 0.080293174 |
| homeostatic | 9dpa | 30.47691673 | 35.91786036 | 33.19738855 | 0.239269913 |
| homeostatic | 9dpa | 1531.882709 | 1636.173115 | 1584.027912 | 0.094490332 |
| homeostatic | 9dpa | 213.42135 | 229.6894217 | 221.5553858 | 0.102814379 |
| homeostatic | 9dpa | 28.3572735 | 48.52519373 | 38.44123362 | 0.774900928 |
| homeostatic | 9dpa | 16.1363949 | 37.61649071 | 26.8764428 | 1.221751677 |
| homeostatic | 9dpa | 26.68886776 | 31.22851113 | 28.95868945 | 0.223179936 |
| homeostatic | 9dpa | 71.85744124 | 82.77804536 | 77.3177433 | 0.196987943 |
| homeostatic | 9dpa | 299.0272996 | 347.4362492 | 323.2317744 | 0.216923028 |
| homeostatic | 9dpa | 149.7292143 | 169.8130401 | 159.7711272 | 0.181436232 |
| homeostatic | 9dpa | 91.85644484 | 87.81435973 | 89.83540229 | -0.066530907 |
| homeostatic | 9dpa | 552.9209564 | 574.3703408 | 563.6456486 | 0.055183621 |
| homeostatic | 9dpa | 27.01161767 | 36.91055927 | 31.96108847 | 0.447213723 |
| homeostatic | 9dpa | 13.98094884 | 32.64763888 | 23.31429386 | 1.221336646 |
| homeostatic | 9dpa | 117.2684398 | 85.63161321 | 101.4500265 | -0.452118348 |
| homeostatic | 9dpa | 9.24546617 | 21.60273292 | 15.42409955 | 1.222849985 |
| homeostatic | 9dpa | 16.17811346 | 27.74486121 | 21.96148733 | 0.779797277 |
| homeostatic | 9dpa | 16.17811346 | 27.74486121 | 21.96148733 | 0.779797277 |
| homeostatic | 9dpa | 12681.02239 | 11991.54306 | 12336.28272 | -0.080733086 |
| homeostatic | 9dpa | 255.5528578 | 262.8818155 | 259.2173367 | 0.038828669 |
| homeostatic | 9dpa | 199.9308586 | 227.1159129 | 213.5233857 | 0.184811436 |
| homeostatic | 9dpa | 56.82004535 | 37.49889067 | 47.15946801 | -0.598918732 |
| homeostatic | 9dpa | 36.51122624 | 42.02300783 | 39.26711703 | 0.197456807 |
| homeostatic | 9dpa | 32.46901427 | 36.69909623 | 34.58405525 | 0.175881408 |
| homeostatic | 9dpa | 15.33940637 | 31.23377369 | 23.28659003 | 1.023819121 |
| homeostatic | 9dpa | 30.42047385 | 17.23653388 | 23.82850387 | -0.820937422 |
| homeostatic | 9dpa | 685.013478 | 561.38012 | 623.196799 | -0.287933197 |
| homeostatic | 9dpa | 46.07668379 | 53.19289984 | 49.63479181 | 0.199238722 |
| homeostatic | 9dpa | 51.39564794 | 46.66268461 | 49.02916628 | -0.150259656 |
| homeostatic | 9dpa | 88.15137875 | 101.6393897 | 94.89538425 | 0.207270011 |
| homeostatic | 9dpa | 37.12269971 | 27.13367921 | 32.12818946 | -0.449321061 |
| homeostatic | 9dpa | 37.31576828 | 18.34658617 | 27.83117723 | -1.025488666 |
| homeostatic | 9dpa | 210.4772923 | 194.4460879 | 202.4616901 | -0.114741579 |
| homeostatic | 9dpa | 23.09173753 | 46.63918528 | 34.8654614 | 1.014160469 |
| homeostatic | 9dpa | 48556.32572 | 51464.54777 | 50010.43674 | 0.083923324 |
| homeostatic | 9dpa | 36.29158617 | 20.82400607 | 28.55779612 | -0.804357777 |
| homeostatic | 9dpa | 100.8529503 | 133.0318333 | 116.9423918 | 0.398450223 |
| homeostatic | 9dpa | 26.50350726 | 11.35372822 | 18.92861774 | -1.21917138 |
| homeostatic | 9dpa | 46.42983326 | 30.70967981 | 38.56975653 | -0.592971556 |
| homeostatic | 9dpa | 10.91291234 | 25.40006659 | 18.15648947 | 1.219307104 |
| homeostatic | 9dpa | 25.42101785 | 14.71418425 | 20.06760105 | -0.790251333 |
| homeostatic | 9dpa | 67.41099007 | 38.7751863 | 53.09308819 | -0.797524552 |

| | | | | | |
|---|---|---|---|---|---|
| homeostatic | 9dpa | 67.41099007 | 38.7751863 | 53.09308819 | -0.797524552 |
| homeostatic | 9dpa | 67.41099007 | 38.7751863 | 53.09308819 | -0.797524552 |
| homeostatic | 9dpa | 122.375939 | 135.8781872 | 129.1270631 | 0.15129282 |
| homeostatic | 9dpa | 57.43470212 | 87.06657443 | 72.25063827 | 0.600632556 |
| homeostatic | 9dpa | 43.7768928 | 29.25467783 | 36.51578531 | -0.579755554 |
| homeostatic | 9dpa | 29.49051245 | 42.31563533 | 35.90307389 | 0.519881906 |
| homeostatic | 9dpa | 162.4705725 | 144.9308537 | 153.7007131 | -0.168650993 |
| homeostatic | 9dpa | 122.4884837 | 79.5590348 | 101.0237593 | -0.623366293 |
| homeostatic | 9dpa | 30.04506376 | 23.80473498 | 26.92489937 | -0.334342434 |
| homeostatic | 9dpa | 2044.490288 | 2255.056141 | 2149.773215 | 0.141190427 |
| homeostatic | 9dpa | 137.9018687 | 157.4886709 | 147.6952698 | 0.190646984 |
| homeostatic | 9dpa | 26.6478386 | 53.94436928 | 40.29610394 | 1.01781778 |
| homeostatic | 9dpa | 9.019966995 | 21.02583886 | 15.02290293 | 1.218719445 |
| homeostatic | 9dpa | 61.69158335 | 107.587071 | 84.63932716 | 0.802284174 |
| homeostatic | 9dpa | 341.5879069 | 313.4416687 | 327.5147878 | -0.125635485 |
| homeostatic | 9dpa | 116.1006505 | 109.9165218 | 113.0085862 | -0.07680642 |
| homeostatic | 9dpa | 40.38487672 | 17.41909786 | 28.90198729 | -1.215501115 |
| homeostatic | 9dpa | 94.6101157 | 99.34179729 | 96.97595649 | 0.069630826 |
| homeostatic | 9dpa | 67.5213728 | 77.50300019 | 72.51218649 | 0.199440995 |
| homeostatic | 9dpa | 27.58855919 | 16.0207897 | 21.80467445 | -0.787845807 |
| homeostatic | 9dpa | 42.57719578 | 48.32307648 | 45.45013613 | 0.170905512 |
| homeostatic | 9dpa | 36.65681892 | 28.9605506 | 32.80868476 | -0.336065408 |
| homeostatic | 9dpa | 68.52679794 | 75.11631853 | 71.82155824 | 0.128136803 |
| homeostatic | 9dpa | 583.3792509 | 532.2936611 | 557.836456 | -0.131447176 |
| homeostatic | 9dpa | 94.66084758 | 99.14284349 | 96.90184553 | 0.056485578 |
| homeostatic | 9dpa | 35.82843607 | 32.58949187 | 34.20896397 | -0.129882278 |
| homeostatic | 9dpa | 28.39567501 | 26.34988361 | 27.37277931 | -0.116149621 |
| homeostatic | 9dpa | 27.84795496 | 20.05862719 | 23.95329108 | -0.472446403 |
| homeostatic | 9dpa | 71.65073268 | 75.22695325 | 73.43884297 | 0.062599337 |
| homeostatic | 9dpa | 23.29608346 | 54.00911522 | 38.65259934 | 1.213463643 |
| homeostatic | 9dpa | 40.49298742 | 35.67764985 | 38.08531863 | -0.185687018 |
| homeostatic | 9dpa | 29.39743866 | 12.67424466 | 21.03584166 | -1.21467239 |
| homeostatic | 9dpa | 28.28181128 | 42.30022522 | 35.29101825 | 0.579773338 |
| homeostatic | 9dpa | 426.8787791 | 381.7406165 | 404.3096978 | -0.162397123 |
| homeostatic | 9dpa | 69.96483618 | 52.30872599 | 61.13678108 | -0.421232054 |
| homeostatic | 9dpa | 166.1220558 | 124.6259691 | 145.3740125 | -0.413889583 |
| homeostatic | 9dpa | 66.43502825 | 74.93805776 | 70.686543 | 0.175872718 |
| homeostatic | 9dpa | 97.94073692 | 86.67150121 | 92.30611907 | -0.175170359 |
| homeostatic | 9dpa | 16.51147454 | 33.32527313 | 24.91837383 | 1.013451689 |
| homeostatic | 9dpa | 16.51147454 | 33.32527313 | 24.91837383 | 1.013451689 |
| homeostatic | 9dpa | 18.66267188 | 22.6667777 | 20.66472479 | 0.290056839 |
| homeostatic | 9dpa | 44.65542333 | 37.28083776 | 40.96813054 | -0.267798705 |
| homeostatic | 9dpa | 72.1581245 | 31.17101722 | 51.66457086 | -1.21211097 |
| homeostatic | 9dpa | 1281.850301 | 1314.847711 | 1298.349006 | 0.036192668 |
| homeostatic | 9dpa | 1818.641434 | 1881.088159 | 1849.864796 | 0.04915518 |

| | | | | | |
|---|---|---|---|---|---|
| homeostatic | 9dpa | 76.7894537 | 82.62314484 | 79.70629927 | 0.106852852 |
| homeostatic | 9dpa | 49.3655102 | 24.08573771 | 36.72562395 | -1.035839333 |
| homeostatic | 9dpa | 1923.24231 | 1997.044264 | 1960.143287 | 0.055107611 |
| homeostatic | 9dpa | 1245.591275 | 1298.122893 | 1271.857084 | 0.060789936 |
| homeostatic | 9dpa | 25.88932824 | 34.47757114 | 30.18344969 | 0.415870364 |
| homeostatic | 9dpa | 1850.807738 | 1921.687427 | 1886.247582 | 0.054330657 |
| homeostatic | 9dpa | 35.32583983 | 28.9751987 | 32.15051927 | -0.288124737 |
| homeostatic | 9dpa | 97.25566596 | 92.22934189 | 94.74250392 | -0.082440571 |
| homeostatic | 9dpa | 162.0516102 | 155.1980398 | 158.624825 | -0.062698175 |
| homeostatic | 9dpa | 91.96159331 | 80.63075095 | 86.29617213 | -0.188046768 |
| homeostatic | 9dpa | 101.2338692 | 135.9736314 | 118.6037503 | 0.425018126 |
| homeostatic | 9dpa | 92.59990357 | 97.0420343 | 94.82096893 | 0.079097131 |
| homeostatic | 9dpa | 116.786761 | 110.4921084 | 113.6394347 | -0.087100985 |
| homeostatic | 9dpa | 2917.595287 | 2814.544408 | 2866.069848 | -0.051728458 |
| homeostatic | 9dpa | 115.3774031 | 110.4230374 | 112.9002202 | -0.061338377 |
| homeostatic | 9dpa | 31.24606804 | 26.04523498 | 28.64565151 | -0.254143863 |
| homeostatic | 9dpa | 55.70287393 | 41.00713026 | 48.3550021 | -0.446021064 |
| homeostatic | 9dpa | 68.78069261 | 63.6867484 | 66.2337205 | -0.122784314 |
| homeostatic | 9dpa | 11.17274359 | 25.88685385 | 18.52979872 | 1.21232693 |
| homeostatic | 9dpa | 41.31106306 | 36.51821795 | 38.9146405 | -0.186969894 |
| homeostatic | 9dpa | 78.73030789 | 104.5788361 | 91.65457197 | 0.409317139 |
| homeostatic | 9dpa | 20.09510709 | 26.7698402 | 23.43247364 | 0.410326232 |
| homeostatic | 9dpa | 64.66844295 | 71.86625081 | 68.26734688 | 0.152516786 |
| homeostatic | 9dpa | 62.78596318 | 41.82483616 | 52.30539967 | -0.585311623 |
| homeostatic | 9dpa | 29.46862978 | 44.7697307 | 37.11918024 | 0.604708795 |
| homeostatic | 9dpa | 176.6847139 | 89.54027496 | 133.1124944 | -0.981205782 |
| homeostatic | 9dpa | 523.867353 | 547.9549405 | 535.9111467 | 0.062973295 |
| homeostatic | 9dpa | 38.02169079 | 34.7446551 | 36.38317294 | -0.112231253 |
| homeostatic | 9dpa | 284.9152897 | 307.5478993 | 296.2315945 | 0.10960668 |
| homeostatic | 9dpa | 130.3492719 | 74.04485974 | 102.1970658 | -0.815584946 |
| homeostatic | 9dpa | 32.24580088 | 36.41521941 | 34.33051014 | 0.164638409 |
| homeostatic | 9dpa | 21.02730772 | 27.40309679 | 24.21520225 | 0.382236383 |
| homeostatic | 9dpa | 43.1966195 | 50.49406851 | 46.84534401 | 0.228896396 |
| homeostatic | 9dpa | 30.95562994 | 20.81774993 | 25.88668993 | -0.575490394 |
| homeostatic | 9dpa | 7.666971945 | 17.81135192 | 12.73916193 | 1.212373395 |
| homeostatic | 9dpa | 43.85563649 | 39.36672683 | 41.61118166 | -0.14584692 |
| homeostatic | 9dpa | 28.24487047 | 38.64907188 | 33.44697117 | 0.450188818 |
| homeostatic | 9dpa | 230.3196395 | 193.1979641 | 211.7588018 | -0.253245377 |
| homeostatic | 9dpa | 85.74300901 | 94.14246064 | 89.94273482 | 0.130938845 |
| homeostatic | 9dpa | 54.69447891 | 60.99608214 | 57.84528052 | 0.149008502 |
| homeostatic | 9dpa | 49.17216151 | 45.06847457 | 47.12031804 | -0.13029577 |
| homeostatic | 9dpa | 24.7741476 | 12.22392832 | 18.49903796 | -1.023553638 |
| homeostatic | 9dpa | 472.0866979 | 430.3995861 | 451.243142 | -0.134974396 |
| homeostatic | 9dpa | 124.8866095 | 134.1974331 | 129.5420213 | 0.097936842 |
| homeostatic | 9dpa | 40.72631651 | 45.03572323 | 42.88101987 | 0.132038294 |

| | | | | | |
|---|---|---|---|---|---|
| homeostatic | 9dpa | 133.0999153 | 148.2246747 | 140.662295 | 0.152013268 |
| homeostatic | 9dpa | 24.32582235 | 41.78778092 | 33.05680163 | 0.779729679 |
| homeostatic | 9dpa | 73.57040261 | 89.5688734 | 81.569638 | 0.284240944 |
| homeostatic | 9dpa | 42.01522312 | 20.90540514 | 31.46031413 | -1.006346296 |
| homeostatic | 9dpa | 169.8134606 | 180.7760598 | 175.2947602 | 0.085984189 |
| homeostatic | 9dpa | 145.1338229 | 156.8315886 | 150.9827058 | 0.115113776 |
| homeostatic | 9dpa | 29.19788552 | 35.81759953 | 32.50774253 | 0.303068123 |
| homeostatic | 9dpa | 119.4495248 | 51.79003687 | 85.61978083 | -1.205451112 |
| homeostatic | 9dpa | 16.14224458 | 27.52644927 | 21.83434693 | 0.770245692 |
| homeostatic | 9dpa | 102.6590132 | 108.2772951 | 105.4681541 | 0.069776803 |
| homeostatic | 9dpa | 83.53728312 | 161.7570102 | 122.6471467 | 0.953187106 |
| homeostatic | 9dpa | 83.53728312 | 161.7570102 | 122.6471467 | 0.953187106 |
| homeostatic | 9dpa | 40.38465188 | 36.77798322 | 38.58131755 | -0.132726108 |
| homeostatic | 9dpa | 39.12365514 | 34.05258692 | 36.58812103 | -0.193375138 |
| homeostatic | 9dpa | 204.0568903 | 189.8462445 | 196.9515674 | -0.100453224 |
| homeostatic | 9dpa | 35.05492685 | 60.27053229 | 47.66272957 | 0.782827637 |
| homeostatic | 9dpa | 104.9475373 | 99.04464845 | 101.9960929 | -0.068825437 |
| homeostatic | 9dpa | 22.54991749 | 44.77213727 | 33.66102738 | 0.988553206 |
| homeostatic | 9dpa | 62.40089305 | 65.31027724 | 63.85558515 | 0.071003932 |
| homeostatic | 9dpa | 210.8257123 | 230.8350825 | 220.8303974 | 0.128825156 |
| homeostatic | 9dpa | 25.02828147 | 12.39295535 | 18.71061841 | -1.015912038 |
| homeostatic | 9dpa | 17.80567713 | 41.02813264 | 29.41690488 | 1.204545905 |
| homeostatic | 9dpa | 36.59181453 | 32.50943913 | 34.55062683 | -0.164233256 |
| homeostatic | 9dpa | 77.38503443 | 72.55465617 | 74.9698453 | -0.095979593 |
| homeostatic | 9dpa | 433.6559075 | 447.8810207 | 440.7684641 | 0.044878457 |
| homeostatic | 9dpa | 77.47310223 | 80.26478998 | 78.8689461 | 0.06486621 |
| homeostatic | 9dpa | 30.74834273 | 33.78050647 | 32.2644246 | 0.12758376 |
| homeostatic | 9dpa | 131.4454809 | 122.3963518 | 126.9209164 | -0.099556027 |
| homeostatic | 9dpa | 324.7660971 | 340.0895452 | 332.4278212 | 0.06691251 |
| homeostatic | 9dpa | 66.99080872 | 38.63907128 | 52.81494 | -0.79238814 |
| homeostatic | 9dpa | 17.19665752 | 23.12554049 | 20.161099 | 0.427488013 |
| homeostatic | 9dpa | 34.57317957 | 32.66543844 | 33.61930901 | -0.100239351 |
| homeostatic | 9dpa | 50.72624173 | 45.39597268 | 48.06110721 | -0.166162555 |
| homeostatic | 9dpa | 42.20551148 | 45.27721959 | 43.74136554 | 0.115458237 |
| homeostatic | 9dpa | 27.91765891 | 47.00991681 | 37.46378786 | 0.752027738 |
| homeostatic | 9dpa | 85.80684314 | 94.96919971 | 90.38802143 | 0.143129004 |
| homeostatic | 9dpa | 85.80684314 | 94.96919971 | 90.38802143 | 0.143129004 |
| homeostatic | 9dpa | 85.80684314 | 94.96919971 | 90.38802143 | 0.143129004 |
| homeostatic | 9dpa | 85.80684314 | 94.96919971 | 90.38802143 | 0.143129004 |
| homeostatic | 9dpa | 55.6660425 | 27.80070719 | 41.73337485 | -1.002497377 |
| homeostatic | 9dpa | 30.09405267 | 32.56696164 | 31.33050715 | 0.117816224 |
| homeostatic | 9dpa | 22.76950392 | 27.97231278 | 25.37090835 | 0.28312916 |
| homeostatic | 9dpa | 81.54550677 | 88.55739807 | 85.05145242 | 0.114794133 |
| homeostatic | 9dpa | 26.24392286 | 32.50958993 | 29.3767564 | 0.310331255 |
| homeostatic | 9dpa | 21.21505799 | 31.69002564 | 26.45254181 | 0.579392549 |

| | | | | | |
|---|---|---|---|---|---|
| homeostatic | 9dpa | 73.02686944 | 42.51771328 | 57.77229136 | -0.779759057 |
| homeostatic | 9dpa | 36.40414392 | 33.82465341 | 35.11439867 | -0.1048256 |
| homeostatic | 9dpa | 31.74465213 | 62.97054476 | 47.35759845 | 0.988311801 |
| homeostatic | 9dpa | 24.75765083 | 29.29693861 | 27.02729472 | 0.249206319 |
| homeostatic | 9dpa | 275.4327973 | 318.4234583 | 296.9281278 | 0.210070389 |
| homeostatic | 9dpa | 35.05035697 | 17.64346204 | 26.34690951 | -0.988636191 |
| homeostatic | 9dpa | 91.3509513 | 99.81313808 | 95.58204469 | 0.126051094 |
| homeostatic | 9dpa | 50.4417043 | 43.85962151 | 47.1506629 | -0.201223302 |
| homeostatic | 9dpa | 720.9088664 | 754.9361895 | 737.9225279 | 0.064663726 |
| homeostatic | 9dpa | 334.7709468 | 391.8636645 | 363.3173056 | 0.227024702 |
| homeostatic | 9dpa | 41.89413291 | 34.4107045 | 38.15241871 | -0.283855682 |
| homeostatic | 9dpa | 47.47487287 | 55.37083082 | 51.42285185 | 0.213233057 |
| homeostatic | 9dpa | 248.6744111 | 260.9299379 | 254.8021745 | 0.07020321 |
| homeostatic | 9dpa | 52.9932311 | 40.16511904 | 46.57917507 | -0.396780423 |
| homeostatic | 9dpa | 25.00054082 | 10.86710665 | 17.93382374 | -1.201365414 |
| homeostatic | 9dpa | 190.7582736 | 178.0610069 | 184.4096402 | -0.102936914 |
| homeostatic | 9dpa | 74.54041071 | 115.0051702 | 94.77279048 | 0.62502933 |
| homeostatic | 9dpa | 60.36824596 | 39.07117232 | 49.71970914 | -0.625133899 |
| homeostatic | 9dpa | 54.10150105 | 62.66812775 | 58.3848144 | 0.20969233 |
| homeostatic | 9dpa | 23.43580079 | 15.41726113 | 19.42653096 | -0.604518993 |
| homeostatic | 9dpa | 63.74546092 | 71.87870822 | 67.81208457 | 0.164636322 |
| homeostatic | 9dpa | 116.7515023 | 121.8230223 | 119.2872623 | 0.063827401 |
| homeostatic | 9dpa | 108.1592929 | 169.8290738 | 138.9941834 | 0.650972305 |
| homeostatic | 9dpa | 274.7920699 | 291.3737932 | 283.0829315 | 0.080776271 |
| homeostatic | 9dpa | 50.51184885 | 76.93153748 | 63.72169317 | 0.606979986 |
| homeostatic | 9dpa | 31.40202128 | 29.25199754 | 30.32700941 | -0.114877739 |
| homeostatic | 9dpa | 5686.452985 | 5403.197255 | 5544.82512 | -0.073638902 |
| homeostatic | 9dpa | 272.6506332 | 310.5986304 | 291.6246318 | 0.187498426 |
| homeostatic | 9dpa | 101.6066619 | 117.7551039 | 109.6808829 | 0.21248583 |
| homeostatic | 9dpa | 120.4225366 | 128.9967362 | 124.7096364 | 0.098320666 |
| homeostatic | 9dpa | 17.4086935 | 39.95138464 | 28.68003907 | 1.198702654 |
| homeostatic | 9dpa | 18.44801848 | 36.67959484 | 27.56380666 | 0.991603651 |
| homeostatic | 9dpa | 9.873587355 | 22.6891969 | 16.28139213 | 1.200466597 |
| homeostatic | 9dpa | 11.95145627 | 27.49510899 | 19.72328263 | 1.199593089 |
| homeostatic | 9dpa | 176.6256854 | 166.0157371 | 171.3207113 | -0.084126171 |
| homeostatic | 9dpa | 33.60518941 | 14.64696983 | 24.12607962 | -1.197840074 |
| homeostatic | 9dpa | 30.09321968 | 39.21335662 | 34.65328815 | 0.380884028 |
| homeostatic | 9dpa | 96.37754528 | 80.50092053 | 88.43923291 | -0.262608052 |
| homeostatic | 9dpa | 96.37754528 | 80.50092053 | 88.43923291 | -0.262608052 |
| homeostatic | 9dpa | 96.37754528 | 80.50092053 | 88.43923291 | -0.262608052 |
| homeostatic | 9dpa | 31.16157268 | 26.87219188 | 29.01688228 | -0.215403223 |
| homeostatic | 9dpa | 391.9190852 | 367.3615256 | 379.6403054 | -0.091230864 |
| homeostatic | 9dpa | 43.64655862 | 31.98759597 | 37.81707729 | -0.444071416 |
| homeostatic | 9dpa | 38.83993451 | 41.15053867 | 39.99523659 | 0.083027384 |
| homeostatic | 9dpa | 21.99099459 | 14.764619 | 18.3778068 | -0.572414421 |

| | | | | | |
|---|---|---|---|---|---|
| homeostatic | 9dpa | 340.8024496 | 348.1170924 | 344.459771 | 0.029532317 |
| homeostatic | 9dpa | 3180.519869 | 3130.396791 | 3155.45833 | -0.024029167 |
| homeostatic | 9dpa | 53.18752752 | 61.88674721 | 57.53713736 | 0.218706833 |
| homeostatic | 9dpa | 21.0974833 | 24.89140054 | 22.99444192 | 0.238241836 |
| homeostatic | 9dpa | 30.89338696 | 70.72174225 | 50.80756461 | 1.19380396 |
| homeostatic | 9dpa | 54.49764792 | 59.54535346 | 57.02150069 | 0.137901452 |
| homeostatic | 9dpa | 26.94543365 | 13.52429391 | 20.23486378 | -0.990446505 |
| homeostatic | 9dpa | 763.7683543 | 702.9596624 | 733.3640084 | -0.11991471 |
| homeostatic | 9dpa | 68.94594564 | 74.38310495 | 71.66452529 | 0.114055523 |
| homeostatic | 9dpa | 290.9127944 | 297.0653879 | 293.9890911 | 0.033800517 |
| homeostatic | 9dpa | 2717.907476 | 3000.116369 | 2859.011923 | 0.142743041 |
| homeostatic | 9dpa | 47.43397788 | 40.32384802 | 43.87891295 | -0.237475646 |
| homeostatic | 9dpa | 71.94919793 | 52.69143057 | 62.32031425 | -0.452904088 |
| homeostatic | 9dpa | 35.12544582 | 23.31063678 | 29.2180413 | -0.594598633 |
| homeostatic | 9dpa | 94.9177332 | 91.20312413 | 93.06042866 | -0.068956591 |
| homeostatic | 9dpa | 513.5251687 | 474.9335809 | 494.2293748 | -0.11427038 |
| homeostatic | 9dpa | 42.84463258 | 37.59504662 | 40.2198396 | -0.198469492 |
| homeostatic | 9dpa | 51.57901693 | 68.09971766 | 59.83936729 | 0.401524087 |
| homeostatic | 9dpa | 303.6816632 | 325.4504098 | 314.5660365 | 0.096065367 |
| homeostatic | 9dpa | 366.0908626 | 357.4302034 | 361.760533 | -0.039322112 |
| homeostatic | 9dpa | 289.1456251 | 249.8964633 | 269.5210442 | -0.208843354 |
| homeostatic | 9dpa | 804.3354233 | 871.1923008 | 837.7638621 | 0.113963466 |
| homeostatic | 9dpa | 312.2823828 | 291.8092674 | 302.0458251 | -0.098546323 |
| homeostatic | 9dpa | 26.58045498 | 30.55998955 | 28.57022227 | 0.189725898 |
| homeostatic | 9dpa | 39.29361014 | 33.63318853 | 36.46339933 | -0.229595884 |
| homeostatic | 9dpa | 12.67163004 | 25.33422062 | 19.00292533 | 0.999901507 |
| homeostatic | 9dpa | 28.42477132 | 23.52685401 | 25.97581267 | -0.273774656 |
| homeostatic | 9dpa | 52.39052169 | 31.07190132 | 41.7312115 | -0.752422838 |
| homeostatic | 9dpa | 79.41467601 | 93.70462622 | 86.55965111 | 0.240771192 |
| homeostatic | 9dpa | 281.241048 | 259.0021371 | 270.1215925 | -0.119166674 |
| homeostatic | 9dpa | 168.0732065 | 110.4457005 | 139.2594535 | -0.606098034 |
| homeostatic | 9dpa | 37.41413734 | 16.36272597 | 26.88843165 | -1.190937308 |
| homeostatic | 9dpa | 20.28416591 | 26.3761372 | 23.33015156 | 0.378232277 |
| homeostatic | 9dpa | 43.78447692 | 40.80304264 | 42.29375978 | -0.108459549 |
| homeostatic | 9dpa | 59.5900462 | 49.35501227 | 54.47252923 | -0.271465563 |
| homeostatic | 9dpa | 65.83839552 | 38.27430889 | 52.0563522 | -0.782637264 |
| homeostatic | 9dpa | 37.17154785 | 43.59301607 | 40.38228196 | 0.22596511 |
| homeostatic | 9dpa | 29.98280847 | 15.19445478 | 22.58863162 | -0.978889863 |
| homeostatic | 9dpa | 50.5311881 | 56.25256639 | 53.39187724 | 0.151704319 |
| homeostatic | 9dpa | 61.42628269 | 52.80743435 | 57.11685852 | -0.219238028 |
| homeostatic | 9dpa | 218.54446 | 199.7097049 | 209.1270825 | -0.131175452 |
| homeostatic | 9dpa | 17.42212231 | 29.58039687 | 23.50125959 | 0.764569199 |
| homeostatic | 9dpa | 231.9876376 | 222.7365246 | 227.3620811 | -0.058549457 |
| homeostatic | 9dpa | 142.0394573 | 163.4036701 | 152.7215637 | 0.201537049 |
| homeostatic | 9dpa | 91.84323986 | 40.33896346 | 66.09110166 | -1.18787423 |

| | | | | | |
|---|---|---|---|---|---|
| homeostatic | 9dpa | 75.36076545 | 89.07284239 | 82.21680392 | 0.244064842 |
| homeostatic | 9dpa | 47.60711252 | 33.88647107 | 40.74679179 | -0.490594005 |
| homeostatic | 9dpa | 97.76462926 | 84.79322308 | 91.27892617 | -0.210757153 |
| homeostatic | 9dpa | 33.29768207 | 28.48980636 | 30.89374421 | -0.225315321 |
| homeostatic | 9dpa | 70.84017199 | 80.81643416 | 75.82830308 | 0.183713689 |
| homeostatic | 9dpa | 25.34644868 | 16.95171866 | 21.14908367 | -0.584752607 |
| homeostatic | 9dpa | 141.7355919 | 148.7143047 | 145.2249483 | 0.075531243 |
| homeostatic | 9dpa | 41.98588866 | 21.20568536 | 31.59578701 | -0.986880477 |
| homeostatic | 9dpa | 23.84324216 | 26.97570971 | 25.40947594 | 0.178867235 |
| homeostatic | 9dpa | 233.5919625 | 214.6042752 | 224.0981188 | -0.122460427 |
| homeostatic | 9dpa | 46.97006132 | 27.78413174 | 37.37709653 | -0.755152018 |
| homeostatic | 9dpa | 18.05017091 | 35.39168399 | 26.72092745 | 0.971733972 |
| homeostatic | 9dpa | 141.0727867 | 146.018709 | 143.5457478 | 0.055411661 |
| homeostatic | 9dpa | 46.64265784 | 49.75236154 | 48.19750969 | 0.083376041 |
| homeostatic | 9dpa | 51.14023114 | 38.34512019 | 44.74267566 | -0.41522081 |
| homeostatic | 9dpa | 1394.444822 | 1351.78759 | 1373.116206 | -0.043273533 |
| homeostatic | 9dpa | 73.91281979 | 60.77732549 | 67.34507264 | -0.284888045 |
| homeostatic | 9dpa | 254.0208776 | 261.9639212 | 257.9923994 | 0.048986955 |
| homeostatic | 9dpa | 30.02733396 | 33.2173777 | 31.62235583 | 0.125729027 |
| homeostatic | 9dpa | 49.22817007 | 57.94400605 | 53.58608806 | 0.231414852 |
| homeostatic | 9dpa | 10.44839722 | 18.35706204 | 14.40272963 | 0.813523203 |
| homeostatic | 9dpa | 286.1707241 | 299.1733298 | 292.6720269 | 0.058376461 |
| homeostatic | 9dpa | 177.7442628 | 190.1111373 | 183.9277001 | 0.095495514 |
| homeostatic | 9dpa | 70.46705817 | 62.53212494 | 66.49959155 | -0.177392894 |
| homeostatic | 9dpa | 266.4979739 | 248.0242927 | 257.2611333 | -0.103384156 |
| homeostatic | 9dpa | 28.11402256 | 22.58516671 | 25.34959464 | -0.308712739 |
| homeostatic | 9dpa | 27.71884945 | 54.5699376 | 41.14439353 | 0.977234803 |
| homeostatic | 9dpa | 141.0486658 | 123.3378073 | 132.1932365 | -0.193735666 |
| homeostatic | 9dpa | 24.5405736 | 29.04496016 | 26.79276688 | 0.237244012 |
| homeostatic | 9dpa | 63.23026555 | 47.56183158 | 55.39604857 | -0.406583344 |
| homeostatic | 9dpa | 36.85124479 | 27.49348647 | 32.17236563 | -0.418766331 |
| homeostatic | 9dpa | 2482.785378 | 2520.630831 | 2501.708105 | 0.021173088 |
| homeostatic | 9dpa | 2378.33139 | 2445.628495 | 2411.979943 | 0.040162511 |
| homeostatic | 9dpa | 154.8258494 | 186.7840119 | 170.8049307 | 0.271007765 |
| homeostatic | 9dpa | 26.18450664 | 13.19806889 | 19.69128776 | -0.989569052 |
| homeostatic | 9dpa | 142.3638046 | 147.2095868 | 144.7866957 | 0.047734142 |
| homeostatic | 9dpa | 34.00903145 | 45.68314258 | 39.84608702 | 0.426924933 |
| homeostatic | 9dpa | 217.3107327 | 132.9470273 | 175.12888 | -0.708999433 |
| homeostatic | 9dpa | 111.4338673 | 125.6711546 | 118.5525109 | 0.170837061 |
| homeostatic | 9dpa | 82.15983573 | 70.11235517 | 76.13609545 | -0.22905994 |
| homeostatic | 9dpa | 140.0345312 | 150.5820308 | 145.308281 | 0.111449021 |
| homeostatic | 9dpa | 63.68064016 | 36.41881558 | 50.04972787 | -0.806671341 |
| homeostatic | 9dpa | 28.63839521 | 65.06041599 | 46.8494056 | 1.183313734 |
| homeostatic | 9dpa | 106.6246915 | 99.36840243 | 102.996547 | -0.10204996 |
| homeostatic | 9dpa | 70.96407459 | 67.71735497 | 69.34071478 | -0.068913808 |

| | | | | | |
|---|---|---|---|---|---|
| homeostatic | 9dpa | 196.9985819 | 188.6070517 | 192.8028168 | -0.070148434 |
| homeostatic | 9dpa | 24.26665458 | 27.41081046 | 25.83873252 | 0.186908863 |
| homeostatic | 9dpa | 1413.329866 | 967.6078652 | 1190.468865 | -0.546712341 |
| homeostatic | 9dpa | 26.73040253 | 31.59158813 | 29.16099533 | 0.235081322 |
| homeostatic | 9dpa | 33.7658355 | 36.797187 | 35.28151125 | 0.12519983 |
| homeostatic | 9dpa | 451.6731211 | 476.0691972 | 463.8711592 | 0.0788775 |
| homeostatic | 9dpa | 318.7470376 | 306.0082479 | 312.3776428 | -0.060291971 |
| homeostatic | 9dpa | 62.73253935 | 59.83083184 | 61.2816856 | -0.072861599 |
| homeostatic | 9dpa | 76.03580333 | 79.68010151 | 77.85795242 | 0.074010708 |
| homeostatic | 9dpa | 32.57000294 | 23.90354987 | 28.2367764 | -0.45131023 |
| homeostatic | 9dpa | 141.8360688 | 147.9926785 | 144.9143737 | 0.053693298 |
| homeostatic | 9dpa | 139.3059556 | 156.0290981 | 147.6675269 | 0.159197092 |
| homeostatic | 9dpa | 24.61656406 | 32.01760959 | 28.31708683 | 0.376128963 |
| homeostatic | 9dpa | 54.3460822 | 123.2076241 | 88.77685316 | 1.180584985 |
| homeostatic | 9dpa | 53.53261569 | 58.51622836 | 56.02442203 | 0.128999469 |
| homeostatic | 9dpa | 64.50403408 | 52.79251724 | 58.64827566 | -0.292968514 |
| homeostatic | 9dpa | 116.7137739 | 51.50063586 | 84.1072049 | -1.180279916 |
| homeostatic | 9dpa | 701.7421706 | 738.5714915 | 720.1568311 | 0.074073522 |
| homeostatic | 9dpa | 602.0970051 | 637.6707874 | 619.8838962 | 0.084932273 |
| homeostatic | 9dpa | 62.21151967 | 74.37780662 | 68.29466315 | 0.259592806 |
| homeostatic | 9dpa | 39.19686218 | 61.07565242 | 50.1362573 | 0.639819603 |
| homeostatic | 9dpa | 121.0142166 | 135.8505144 | 128.4323655 | 0.165370799 |
| homeostatic | 9dpa | 98.09139174 | 105.5736723 | 101.832532 | 0.102374659 |
| homeostatic | 9dpa | 38.34281516 | 45.16209227 | 41.75245371 | 0.237355055 |
| homeostatic | 9dpa | 23.19819455 | 39.67652018 | 31.43735736 | 0.774380448 |
| homeostatic | 9dpa | 1693.836743 | 1740.527425 | 1717.182084 | 0.040287469 |
| homeostatic | 9dpa | 37.20288525 | 28.15951928 | 32.68120226 | -0.396437928 |
| homeostatic | 9dpa | 154.9277155 | 147.8294614 | 151.3785884 | -0.068070215 |
| homeostatic | 9dpa | 19.48734346 | 44.15721222 | 31.82227784 | 1.179682197 |
| homeostatic | 9dpa | 37.44516855 | 31.61303057 | 34.52909956 | -0.240604549 |
| homeostatic | 9dpa | 86.0635143 | 76.6085175 | 81.3360159 | -0.163636068 |
| homeostatic | 9dpa | 23.53137136 | 32.23590397 | 27.88363767 | 0.455637643 |
| homeostatic | 9dpa | 102.3231777 | 95.17043951 | 98.74680862 | -0.096047482 |
| homeostatic | 9dpa | 19.37888477 | 8.515296168 | 13.94709047 | -1.181937249 |
| homeostatic | 9dpa | 24.14214466 | 14.0500759 | 19.09611028 | -0.774800919 |
| homeostatic | 9dpa | 109.3159877 | 143.0879921 | 126.2019899 | 0.387842173 |
| homeostatic | 9dpa | 97.24645647 | 115.4158373 | 106.3311469 | 0.249354113 |
| homeostatic | 9dpa | 64.89066758 | 69.89067168 | 67.39066963 | 0.103896679 |
| homeostatic | 9dpa | 16.27250257 | 24.29077166 | 20.28163712 | 0.57672861 |
| homeostatic | 9dpa | 89.84173556 | 97.42589869 | 93.63381712 | 0.122716981 |
| homeostatic | 9dpa | 63.3680955 | 70.53977448 | 66.95393499 | 0.163399089 |
| homeostatic | 9dpa | 132.0521402 | 262.5775363 | 197.3148383 | 0.99157236 |
| homeostatic | 9dpa | 62.60383483 | 81.70327442 | 72.15355463 | 0.38547919 |
| homeostatic | 9dpa | 618.109671 | 567.0859512 | 592.5978111 | -0.124084829 |
| homeostatic | 9dpa | 47.3376492 | 31.91863131 | 39.62814025 | -0.566212005 |

| | | | | | |
|---|---|---|---|---|---|
| homeostatic | 9dpa | 49.93051313 | 84.31695316 | 67.12373314 | 0.75564123 |
| homeostatic | 9dpa | 13.9985961 | 24.02250071 | 19.0105484 | 0.777771535 |
| homeostatic | 9dpa | 4109.032505 | 4295.830592 | 4202.431548 | 0.064514344 |
| homeostatic | 9dpa | 68.37385019 | 30.22095307 | 49.29740163 | -1.176574278 |
| homeostatic | 9dpa | 94.78662314 | 99.18974145 | 96.9881823 | 0.058199504 |
| homeostatic | 9dpa | 98.26106375 | 64.43644475 | 81.34875425 | -0.608598006 |
| homeostatic | 9dpa | 44.53494829 | 26.22952967 | 35.38223898 | -0.763569128 |
| homeostatic | 9dpa | 27.28540016 | 61.69620195 | 44.49080105 | 1.176515337 |
| homeostatic | 9dpa | 48.42361797 | 59.18787005 | 53.80574401 | 0.286155049 |
| homeostatic | 9dpa | 61.63386008 | 54.00202151 | 57.8179408 | -0.18994265 |
| homeostatic | 9dpa | 87.46483192 | 51.2734984 | 69.36916516 | -0.770500708 |
| homeostatic | 9dpa | 4632.156656 | 4754.91877 | 4693.537713 | 0.038444084 |
| homeostatic | 9dpa | 32.70792559 | 38.2376934 | 35.4728095 | 0.235836304 |
| homeostatic | 9dpa | 303.9530637 | 317.0324363 | 310.49275 | 0.062146219 |
| homeostatic | 9dpa | 28.29318722 | 24.16530597 | 26.22924659 | -0.237223421 |
| homeostatic | 9dpa | 172.9205093 | 131.2987998 | 152.1096545 | -0.396561779 |
| homeostatic | 9dpa | 59.42227107 | 66.37329495 | 62.89778301 | 0.149180968 |
| homeostatic | 9dpa | 104.4257326 | 87.47622535 | 95.95097895 | -0.255673733 |
| homeostatic | 9dpa | 76.06224379 | 55.70149608 | 65.88186994 | -0.448077002 |
| homeostatic | 9dpa | 19.13856027 | 32.28444249 | 25.71150138 | 0.754283065 |
| homeostatic | 9dpa | 33.26696971 | 29.77865949 | 31.5228146 | -0.16340584 |
| homeostatic | 9dpa | 21.85001285 | 32.77262646 | 27.31131966 | 0.583106884 |
| homeostatic | 9dpa | 72.21870999 | 80.05011688 | 76.13441343 | 0.147389443 |
| homeostatic | 9dpa | 44.74640221 | 49.46878121 | 47.10759171 | 0.146576909 |
| homeostatic | 9dpa | 954.9450818 | 922.0289373 | 938.4870095 | -0.049580734 |
| homeostatic | 9dpa | 271.2995494 | 259.5003027 | 265.399926 | -0.06441517 |
| homeostatic | 9dpa | 1233.672626 | 1195.694921 | 1214.683773 | -0.043335916 |
| homeostatic | 9dpa | 58.89775866 | 50.22590946 | 54.56183406 | -0.230711006 |
| homeostatic | 9dpa | 36.32835132 | 20.8553376 | 28.59184446 | -0.802165192 |
| homeostatic | 9dpa | 29.88059331 | 58.14954919 | 44.01507125 | 0.961016514 |
| homeostatic | 9dpa | 81.60480854 | 91.92245066 | 86.7636296 | 0.1709811 |
| homeostatic | 9dpa | 13.5112248 | 27.09674604 | 20.30398542 | 1.002958223 |
| homeostatic | 9dpa | 41.5761187 | 18.42683301 | 30.00147586 | -1.174138753 |
| homeostatic | 9dpa | 164.591836 | 180.299367 | 172.4456015 | 0.13308752 |
| homeostatic | 9dpa | 69.80946353 | 64.18772825 | 66.99859589 | -0.125143841 |
| homeostatic | 9dpa | 36.35326933 | 33.60414203 | 34.97870568 | -0.098677943 |
| homeostatic | 9dpa | 714.7946628 | 638.6450212 | 676.719842 | -0.16307193 |
| homeostatic | 9dpa | 54.9343462 | 73.92344533 | 64.42889576 | 0.426761693 |
| homeostatic | 9dpa | 30.95198485 | 15.86366329 | 23.40782407 | -0.96279282 |
| homeostatic | 9dpa | 3977.167842 | 4155.176367 | 4066.172104 | 0.063035972 |
| homeostatic | 9dpa | 531.9366268 | 523.472808 | 527.7047174 | -0.027640825 |
| homeostatic | 9dpa | 26.80824718 | 40.53117606 | 33.66971162 | 0.593546301 |
| homeostatic | 9dpa | 25.25211779 | 18.98043732 | 22.11627755 | -0.413609596 |
| homeostatic | 9dpa | 2154.574508 | 2058.787393 | 2106.680951 | -0.06468948 |
| homeostatic | 9dpa | 96.75831381 | 56.43975965 | 76.59903673 | -0.777858108 |

| | | | | | |
|---|---|---|---|---|---|
| homeostatic | 9dpa | 96.56034071 | 64.00535879 | 80.28284975 | -0.593913345 |
| homeostatic | 9dpa | 75.89988234 | 85.76427901 | 80.83208067 | 0.176711135 |
| homeostatic | 9dpa | 123.2247828 | 95.20412419 | 109.2144535 | -0.370742476 |
| homeostatic | 9dpa | 414.0299716 | 424.8297555 | 419.4298636 | 0.036727006 |
| homeostatic | 9dpa | 63.48645235 | 73.91194961 | 68.69920098 | 0.221193425 |
| homeostatic | 9dpa | 67.83405186 | 59.20959183 | 63.52182184 | -0.186615406 |
| homeostatic | 9dpa | 78.0799008 | 52.42048513 | 65.25019297 | -0.573798448 |
| homeostatic | 9dpa | 369.7005992 | 405.9721689 | 387.836384 | 0.134554683 |
| homeostatic | 9dpa | 51.0186563 | 25.98098855 | 38.49982243 | -0.972074276 |
| homeostatic | 9dpa | 17.54033106 | 30.37710727 | 23.95871916 | 0.790555039 |
| homeostatic | 9dpa | 141.2003646 | 148.3778205 | 144.7890925 | 0.073658749 |
| homeostatic | 9dpa | 256.2572582 | 275.873535 | 266.0653966 | 0.107535795 |
| homeostatic | 9dpa | 479.4887515 | 504.2066037 | 491.8476776 | 0.074166904 |
| homeostatic | 9dpa | 56.45841377 | 66.08759452 | 61.27300414 | 0.22942976 |
| homeostatic | 9dpa | 139.2285802 | 150.535779 | 144.8821796 | 0.114479155 |
| homeostatic | 9dpa | 88.8237831 | 94.13011049 | 91.4769468 | 0.085566128 |
| homeostatic | 9dpa | 148.8778481 | 166.221936 | 157.549892 | 0.157969025 |
| homeostatic | 9dpa | 1489.698352 | 1550.273648 | 1519.986 | 0.056910343 |
| homeostatic | 9dpa | 105.0665888 | 128.0438717 | 116.5552302 | 0.286786285 |
| homeostatic | 9dpa | 35.21571598 | 37.86132233 | 36.53851915 | 0.100046564 |
| homeostatic | 9dpa | 113.88197 | 107.3522341 | 110.6171021 | -0.091224622 |
| homeostatic | 9dpa | 107.4942433 | 101.6911322 | 104.5926878 | -0.087897264 |
| homeostatic | 9dpa | 67.06322161 | 50.46583791 | 58.76452976 | -0.411764133 |
| homeostatic | 9dpa | 35.33209584 | 20.54949708 | 27.94079646 | -0.779747242 |
| homeostatic | 9dpa | 28.7738152 | 36.79648989 | 32.78515255 | 0.358829608 |
| homeostatic | 9dpa | 128.2927998 | 138.2758618 | 133.2843308 | 0.10583326 |
| homeostatic | 9dpa | 147.4964512 | 142.426215 | 144.9613331 | -0.044286916 |
| homeostatic | 9dpa | 12168.51135 | 12691.85591 | 12430.18363 | 0.06083622 |
| homeostatic | 9dpa | 210.4758903 | 227.0573697 | 218.76663 | 0.109193113 |
| homeostatic | 9dpa | 49.76754419 | 44.28164901 | 47.0245966 | -0.1647879 |
| homeostatic | 9dpa | 182.9500676 | 197.3906764 | 190.170372 | 0.111308573 |
| homeostatic | 9dpa | 40.24122618 | 36.93604337 | 38.58863478 | -0.105756279 |
| homeostatic | 9dpa | 2059.562617 | 2100.075857 | 2079.819237 | 0.027031696 |
| homeostatic | 9dpa | 42.12551787 | 21.37221867 | 31.74886827 | -0.976829771 |
| homeostatic | 9dpa | 50.00247796 | 29.36774148 | 39.68510972 | -0.770523576 |
| homeostatic | 9dpa | 491.6427798 | 448.3716803 | 470.00723 | -0.134202197 |
| homeostatic | 9dpa | 41.74968947 | 44.4821124 | 43.11590094 | 0.093975557 |
| homeostatic | 9dpa | 9.737479679 | 21.87983235 | 15.80865602 | 1.169560453 |
| homeostatic | 9dpa | 37.39821964 | 19.13555736 | 28.2668885 | -0.966515614 |
| homeostatic | 9dpa | 39.66204326 | 47.99815493 | 43.8300991 | 0.278583288 |
| homeostatic | 9dpa | 52.55026602 | 46.20250902 | 49.37638752 | -0.187308789 |
| homeostatic | 9dpa | 8.597364135 | 19.32457335 | 13.96096874 | 1.169744046 |
| homeostatic | 9dpa | 34.61645667 | 17.6984587 | 26.15745769 | -0.964115627 |
| homeostatic | 9dpa | 416.3620826 | 399.1303315 | 407.7462071 | -0.059990794 |
| homeostatic | 9dpa | 194.9604644 | 206.9556284 | 200.9580464 | 0.088681274 |

| | | | | | |
|---|---|---|---|---|---|
| homeostatic | 9dpa | 128.6234687 | 142.3367527 | 135.4801107 | 0.142284404 |
| homeostatic | 9dpa | 402.2387288 | 569.417657 | 485.8281929 | 0.501435592 |
| homeostatic | 9dpa | 1209.940627 | 1186.734571 | 1198.337599 | -0.02724043 |
| homeostatic | 9dpa | 57.48988186 | 76.63794081 | 67.06391133 | 0.413520939 |
| homeostatic | 9dpa | 21.68540177 | 26.28943581 | 23.98741879 | 0.282204908 |
| homeostatic | 9dpa | 77.21132819 | 117.5808668 | 97.3960975 | 0.605990552 |
| homeostatic | 9dpa | 2344.903204 | 2436.725821 | 2390.814513 | 0.055391897 |
| homeostatic | 9dpa | 191.8834436 | 177.8068673 | 184.8451555 | -0.115761625 |
| homeostatic | 9dpa | 176.2423324 | 169.9852118 | 173.1137721 | -0.051361926 |
| homeostatic | 9dpa | 53.75534611 | 81.83800867 | 67.79667739 | 0.60734851 |
| homeostatic | 9dpa | 27.36743048 | 46.70173015 | 37.03458032 | 0.770125975 |
| homeostatic | 9dpa | 63.47027266 | 47.05452421 | 55.26239844 | -0.429287645 |
| homeostatic | 9dpa | 44.29737314 | 38.60427436 | 41.45082375 | -0.195686645 |
| homeostatic | 9dpa | 33.88641581 | 57.0741377 | 45.48027675 | 0.752675431 |
| homeostatic | 9dpa | 533.8938978 | 487.8410262 | 510.867462 | -0.129276265 |
| homeostatic | 9dpa | 397.7067634 | 382.1934636 | 389.9501135 | -0.058127602 |
| homeostatic | 9dpa | 31.50547058 | 61.66961459 | 46.58754258 | 0.967918756 |
| homeostatic | 9dpa | 119.9803338 | 127.7528909 | 123.8666124 | 0.095583513 |
| homeostatic | 9dpa | 15.1199368 | 26.14855207 | 20.63424443 | 0.788693323 |
| homeostatic | 9dpa | 88.00336176 | 77.56902074 | 82.78619125 | -0.188262688 |
| homeostatic | 9dpa | 290.6669251 | 242.7597357 | 266.7133304 | -0.258700902 |
| homeostatic | 9dpa | 26.94598646 | 35.66480577 | 31.30539611 | 0.404098397 |
| homeostatic | 9dpa | 47.85270605 | 43.97950287 | 45.91610446 | -0.134572766 |
| homeostatic | 9dpa | 31.06647074 | 26.21899056 | 28.64273065 | -0.247911414 |
| homeostatic | 9dpa | 58.03322459 | 129.8355897 | 93.93440716 | 1.161719579 |
| homeostatic | 9dpa | 70.22941642 | 61.62302375 | 65.92622008 | -0.189050183 |
| homeostatic | 9dpa | 726.5330495 | 754.4318356 | 740.4824426 | 0.056169512 |
| homeostatic | 9dpa | 38.09651058 | 41.75272115 | 39.92461587 | 0.122123935 |
| homeostatic | 9dpa | 385.6404313 | 274.01987 | 329.8301507 | -0.493227464 |
| homeostatic | 9dpa | 22.73298392 | 27.3999951 | 25.06648951 | 0.273438833 |
| homeostatic | 9dpa | 670.6943473 | 690.7850583 | 680.7397028 | 0.044514862 |
| homeostatic | 9dpa | 24.85024068 | 42.42960134 | 33.63992101 | 0.771805473 |
| homeostatic | 9dpa | 310.6821538 | 351.4448794 | 331.0635166 | 0.177310784 |
| homeostatic | 9dpa | 20.57460884 | 27.01353349 | 23.79407116 | 0.393499446 |
| homeostatic | 9dpa | 56.37549813 | 60.09037418 | 58.23293615 | 0.087792446 |
| homeostatic | 9dpa | 18.70784973 | 41.87338152 | 30.29061562 | 1.161799665 |
| homeostatic | 9dpa | 52.23187974 | 59.60752914 | 55.91970444 | 0.185182713 |
| homeostatic | 9dpa | 48.31371984 | 52.65769695 | 50.4857084 | 0.118291773 |
| homeostatic | 9dpa | 16.41956224 | 32.21762235 | 24.3185923 | 0.973219604 |
| homeostatic | 9dpa | 19.79495138 | 28.65016613 | 24.22255875 | 0.535434835 |
| homeostatic | 9dpa | 115.84535 | 138.9176152 | 127.3814826 | 0.260189687 |
| homeostatic | 9dpa | 408.2810324 | 289.5750934 | 348.9280629 | -0.495364242 |
| homeostatic | 9dpa | 137.7715585 | 104.8980733 | 121.3348159 | -0.392751865 |
| homeostatic | 9dpa | 93.5438051 | 106.9455193 | 100.2446622 | 0.189578989 |
| homeostatic | 9dpa | 94.61835861 | 88.46438551 | 91.54137206 | -0.102019837 |

| | | | | | |
|---|---|---|---|---|---|
| homeostatic | 9dpa | 27.70706995 | 33.57872329 | 30.64289662 | 0.273863906 |
| homeostatic | 9dpa | 12850.2093 | 12515.5438 | 12682.87655 | -0.037853231 |
| homeostatic | 9dpa | 20.29816856 | 34.01807518 | 27.15812187 | 0.746606261 |
| homeostatic | 9dpa | 25.75782203 | 30.94372574 | 28.35077388 | 0.271908468 |
| homeostatic | 9dpa | 29.90255706 | 38.76383229 | 34.33319467 | 0.374368031 |
| homeostatic | 9dpa | 51.4578024 | 114.7985082 | 83.12815529 | 1.157469496 |
| homeostatic | 9dpa | 33.50163362 | 37.74633432 | 35.62398397 | 0.181482275 |
| homeostatic | 9dpa | 79.82489598 | 66.93170392 | 73.37829995 | -0.252643405 |
| homeostatic | 9dpa | 63.86756412 | 32.55848535 | 48.21302473 | -0.970261428 |
| homeostatic | 9dpa | 36.37167039 | 41.33817027 | 38.85492033 | 0.175109023 |
| homeostatic | 9dpa | 56.91746352 | 63.22811987 | 60.07279169 | 0.163602293 |
| homeostatic | 9dpa | 36.36095984 | 28.30884011 | 32.33489998 | -0.365256469 |
| homeostatic | 9dpa | 20.81536929 | 40.60006476 | 30.70771702 | 0.962379286 |
| homeostatic | 9dpa | 537.7363742 | 581.110958 | 559.4236661 | 0.111471543 |
| homeostatic | 9dpa | 56.25906633 | 53.28144637 | 54.77025635 | -0.075348681 |
| homeostatic | 9dpa | 1034.522726 | 1061.535672 | 1048.029199 | 0.035948277 |
| homeostatic | 9dpa | 7.666971945 | 17.16933388 | 12.41815291 | 1.16033067 |
| homeostatic | 9dpa | 56.90172926 | 50.81481088 | 53.85827007 | -0.16262641 |
| homeostatic | 9dpa | 50.06375162 | 75.10443063 | 62.58409113 | 0.585721053 |
| homeostatic | 9dpa | 87.2835641 | 115.715953 | 101.4997586 | 0.405999927 |
| homeostatic | 9dpa | 19.30675982 | 11.40702731 | 15.35689356 | -0.751882475 |
| homeostatic | 9dpa | 697.5869686 | 654.5080061 | 676.0474873 | -0.091549932 |
| homeostatic | 9dpa | 31.17075843 | 28.80922965 | 29.98999404 | -0.108667694 |
| homeostatic | 9dpa | 162.4056708 | 217.8023735 | 190.1040221 | 0.4228081 |
| homeostatic | 9dpa | 65.17227059 | 33.4385416 | 49.30540609 | -0.962854995 |
| homeostatic | 9dpa | 2056.378377 | 2113.933635 | 2085.156006 | 0.040283721 |
| homeostatic | 9dpa | 270.2874809 | 246.4244647 | 258.3559728 | -0.133671396 |
| homeostatic | 9dpa | 35.31079344 | 38.2366049 | 36.77369917 | 0.110033768 |
| homeostatic | 9dpa | 25.85796894 | 15.15011009 | 20.50403951 | -0.770038415 |
| homeostatic | 9dpa | 122.1461556 | 102.429207 | 112.2876813 | -0.252611658 |
| homeostatic | 9dpa | 19.14162276 | 25.5688891 | 22.35525593 | 0.414234705 |
| homeostatic | 9dpa | 270.6503102 | 254.8332736 | 262.7417919 | -0.087125128 |
| homeostatic | 9dpa | 55.47758293 | 46.90192166 | 51.1897523 | -0.241394084 |
| homeostatic | 9dpa | 46.06392559 | 38.8246866 | 42.4443061 | -0.256479711 |
| homeostatic | 9dpa | 45.52314313 | 37.58714677 | 41.55514495 | -0.27139676 |
| homeostatic | 9dpa | 65.99564038 | 74.69652873 | 70.34608456 | 0.181564866 |
| homeostatic | 9dpa | 53.49327087 | 51.07152212 | 52.28239649 | -0.07397227 |
| homeostatic | 9dpa | 5636.811984 | 5950.898375 | 5793.855179 | 0.078447506 |
| homeostatic | 9dpa | 46005.20435 | 48181.00004 | 47093.1022 | 0.066681065 |
| homeostatic | 9dpa | 494.4502874 | 516.4508846 | 505.450586 | 0.065685639 |
| homeostatic | 9dpa | 65.08985129 | 44.17517433 | 54.63251281 | -0.556343221 |
| homeostatic | 9dpa | 12291.89115 | 13011.81703 | 12651.85409 | 0.082105133 |
| homeostatic | 9dpa | 121.412973 | 111.2959087 | 116.3544408 | -0.120821296 |
| homeostatic | 9dpa | 18.71833203 | 23.24343324 | 20.98088264 | 0.312469728 |
| homeostatic | 9dpa | 43.91830918 | 33.20055378 | 38.55943148 | -0.406951956 |

| | | | | | |
|---|---|---|---|---|---|
| homeostatic | 9dpa | 10.37296204 | 23.16039173 | 16.76667689 | 1.156063403 |
| homeostatic | 9dpa | 33.68926413 | 20.20126 | 26.94526207 | -0.735391261 |
| homeostatic | 9dpa | 768.9304497 | 783.4737023 | 776.202076 | 0.028976242 |
| homeostatic | 9dpa | 42.58646036 | 28.07775536 | 35.33210786 | -0.598377966 |
| homeostatic | 9dpa | 1250.973945 | 1230.83876 | 1240.906353 | -0.022649843 |
| homeostatic | 9dpa | 646.935362 | 685.1621557 | 666.0487589 | 0.083174266 |
| homeostatic | 9dpa | 38.23071532 | 25.89901884 | 32.06486708 | -0.565346361 |
| homeostatic | 9dpa | 30.87254816 | 41.12985529 | 36.00120173 | 0.416587486 |
| homeostatic | 9dpa | 95.9609725 | 105.7751057 | 100.8680391 | 0.141041167 |
| homeostatic | 9dpa | 43.29736085 | 35.04903455 | 39.1731977 | -0.308617993 |
| homeostatic | 9dpa | 85.56925255 | 131.215065 | 108.3921588 | 0.616473399 |
| homeostatic | 9dpa | 11817.75691 | 12108.60773 | 11963.18232 | 0.035161079 |
| homeostatic | 9dpa | 105.0635067 | 94.14907321 | 99.60628994 | -0.154535507 |
| homeostatic | 9dpa | 8707.631359 | 8249.533474 | 8478.582416 | -0.077797235 |
| homeostatic | 9dpa | 56.79141066 | 64.77560394 | 60.7835073 | 0.194912659 |
| homeostatic | 9dpa | 37.6761955 | 63.14275864 | 50.40947707 | 0.744936256 |
| homeostatic | 9dpa | 61.5208589 | 67.64734852 | 64.58410371 | 0.146657988 |
| homeostatic | 9dpa | 69.22434632 | 35.78542293 | 52.50488462 | -0.952102316 |
| homeostatic | 9dpa | 531.9695238 | 522.4270703 | 527.1982971 | -0.026961145 |
| homeostatic | 9dpa | 420.5895976 | 409.7279394 | 415.1587685 | -0.036735461 |
| homeostatic | 9dpa | 58.95211666 | 30.15476037 | 44.55343851 | -0.965741101 |
| homeostatic | 9dpa | 75.80548534 | 44.88345199 | 60.34446867 | -0.755604076 |
| homeostatic | 9dpa | 31.16736544 | 45.75518499 | 38.46127521 | 0.554224246 |
| homeostatic | 9dpa | 44.19003754 | 73.89626547 | 59.04315151 | 0.742224516 |
| homeostatic | 9dpa | 12513.88444 | 12139.68595 | 12326.7852 | -0.043708641 |
| homeostatic | 9dpa | 24.2076069 | 19.95396284 | 22.08078487 | -0.279636612 |
| homeostatic | 9dpa | 31.74622137 | 37.06718537 | 34.40670337 | 0.219590892 |
| homeostatic | 9dpa | 211.4376821 | 174.0395769 | 192.7386295 | -0.281070634 |
| homeostatic | 9dpa | 12.10432118 | 20.02742576 | 16.06587347 | 0.72654087 |
| homeostatic | 9dpa | 153.4472374 | 102.0312842 | 127.7392608 | -0.588268801 |
| homeostatic | 9dpa | 2260.89261 | 2185.658611 | 2223.27561 | -0.048994293 |
| homeostatic | 9dpa | 28.86563384 | 12.99327969 | 20.92945676 | -1.151057935 |
| homeostatic | 9dpa | 65.64407104 | 49.39551321 | 57.51979213 | -0.411854399 |
| homeostatic | 9dpa | 16.62919976 | 36.88901272 | 26.75910624 | 1.150320185 |
| homeostatic | 9dpa | 46.9360335 | 24.36566564 | 35.65084957 | -0.946510956 |
| homeostatic | 9dpa | 45.85120563 | 51.75627084 | 48.80373823 | 0.167246924 |
| homeostatic | 9dpa | 10.53870442 | 23.39696244 | 16.96783343 | 1.151452048 |
| homeostatic | 9dpa | 115.8270905 | 120.5244305 | 118.1757605 | 0.053162302 |
| homeostatic | 9dpa | 520.734631 | 555.3658007 | 538.0502159 | 0.09257484 |
| homeostatic | 9dpa | 1039.825168 | 1015.855835 | 1027.840502 | -0.032431751 |
| homeostatic | 9dpa | 31.46138322 | 33.84480819 | 32.6530957 | 0.104256326 |
| homeostatic | 9dpa | 71.13211699 | 42.04639233 | 56.58925466 | -0.759675433 |
| homeostatic | 9dpa | 126.7781164 | 134.4464861 | 130.6123012 | 0.086718949 |
| homeostatic | 9dpa | 40.39294867 | 47.08256795 | 43.73775831 | 0.217832184 |
| homeostatic | 9dpa | 82.98525907 | 75.84712217 | 79.41619062 | -0.125446717 |

| | | | | | |
|---|---|---|---|---|---|
| homeostatic | 9dpa | 20.78438906 | 13.78864912 | 17.28651909 | -0.590820466 |
| homeostatic | 9dpa | 2756.368645 | 2416.395954 | 2586.3823 | -0.19008362 |
| homeostatic | 9dpa | 147.0794483 | 157.3381481 | 152.2087982 | 0.099499699 |
| homeostatic | 9dpa | 47.98940075 | 24.81593773 | 36.40266924 | -0.952796524 |
| homeostatic | 9dpa | 365.3332335 | 373.2271152 | 369.2801744 | 0.033428009 |
| homeostatic | 9dpa | 61.72879677 | 55.71701665 | 58.72290671 | -0.142046347 |
| homeostatic | 9dpa | 57.68253666 | 26.06051254 | 41.8715246 | -1.146408096 |
| homeostatic | 9dpa | 12.73173106 | 28.19097588 | 20.46135347 | 1.147982018 |
| homeostatic | 9dpa | 69.40637466 | 66.71962552 | 68.06300009 | -0.063765407 |
| homeostatic | 9dpa | 444.8383317 | 428.237832 | 436.5380819 | -0.054836064 |
| homeostatic | 9dpa | 120.2900237 | 108.8436804 | 114.5668521 | -0.14913525 |
| homeostatic | 9dpa | 123.7236553 | 119.3692181 | 121.5464367 | -0.065197528 |
| homeostatic | 9dpa | 48.76799715 | 63.15483052 | 55.96141384 | 0.371210672 |
| homeostatic | 9dpa | 18.17460112 | 27.62629893 | 22.90045003 | 0.607624677 |
| homeostatic | 9dpa | 11.05997201 | 18.67739931 | 14.86868566 | 0.755491559 |
| homeostatic | 9dpa | 39.03149358 | 42.16031019 | 40.59590189 | 0.110831727 |
| homeostatic | 9dpa | 57.17218191 | 48.21081712 | 52.69149952 | -0.240542549 |
| homeostatic | 9dpa | 177.8230003 | 131.2199055 | 154.5214529 | -0.438480302 |
| homeostatic | 9dpa | 47.1666428 | 53.98891953 | 50.57778117 | 0.197435818 |
| homeostatic | 9dpa | 47.28856711 | 50.17833504 | 48.73345108 | 0.079767909 |
| homeostatic | 9dpa | 122.8002084 | 115.4598591 | 119.1300338 | -0.086692259 |
| homeostatic | 9dpa | 393.9108054 | 372.2563059 | 383.0835557 | -0.080146244 |
| homeostatic | 9dpa | 67.56098324 | 45.09879258 | 56.32988791 | -0.579978376 |
| homeostatic | 9dpa | 70.93829575 | 64.61266444 | 67.77548009 | -0.131788188 |
| homeostatic | 9dpa | 57.5492218 | 85.93743774 | 71.74332977 | 0.578782891 |
| homeostatic | 9dpa | 103.7973623 | 121.4537866 | 112.6255744 | 0.227121822 |
| homeostatic | 9dpa | 124.405382 | 56.33402523 | 90.36970361 | -1.143455325 |
| homeostatic | 9dpa | 80.53160651 | 54.64048763 | 67.58604707 | -0.558949516 |
| homeostatic | 9dpa | 199.2741245 | 188.12069 | 193.6974072 | -0.081923814 |
| homeostatic | 9dpa | 36.39090775 | 21.65124033 | 29.02107404 | -0.750791105 |
| homeostatic | 9dpa | 118.7597172 | 131.2657894 | 125.0127533 | 0.144265639 |
| homeostatic | 9dpa | 34.2977245 | 65.53713454 | 49.91742952 | 0.934599877 |
| homeostatic | 9dpa | 370.7303076 | 336.6287691 | 353.6795383 | -0.140056333 |
| homeostatic | 9dpa | 52.84757847 | 71.66075215 | 62.25416531 | 0.440506695 |
| homeostatic | 9dpa | 584.7190671 | 605.7202757 | 595.2196714 | 0.054440156 |
| homeostatic | 9dpa | 2941.755685 | 3057.770013 | 2999.762849 | 0.055888929 |
| homeostatic | 9dpa | 740.0390102 | 767.5540946 | 753.7965524 | 0.054421784 |
| homeostatic | 9dpa | 175.8706696 | 169.534787 | 172.7027283 | -0.051839771 |
| homeostatic | 9dpa | 2707.093459 | 2654.707471 | 2680.900465 | -0.027801866 |
| homeostatic | 9dpa | 39.5011475 | 26.28128192 | 32.89121471 | -0.590120616 |
| homeostatic | 9dpa | 34.43143579 | 31.72533899 | 33.07838739 | -0.122313915 |
| homeostatic | 9dpa | 112.5575563 | 100.0216378 | 106.289597 | -0.168658784 |
| homeostatic | 9dpa | 15.33004353 | 29.70843293 | 22.51923823 | 0.953633693 |
| homeostatic | 9dpa | 59.07922662 | 30.43336222 | 44.75629442 | -0.957902354 |
| homeostatic | 9dpa | 34.19104824 | 39.58816432 | 36.88960628 | 0.218555231 |

| | | | | | |
|---|---|---|---|---|---|
| homeostatic | 9dpa | 416.0183314 | 407.5801075 | 411.7992195 | -0.030642379 |
| homeostatic | 9dpa | 53.43826379 | 57.99067908 | 55.71447144 | 0.112512204 |
| homeostatic | 9dpa | 233.7979655 | 244.4030637 | 239.1005146 | 0.065571439 |
| homeostatic | 9dpa | 53.40021133 | 56.8975605 | 55.14888591 | 0.09194273 |
| homeostatic | 9dpa | 27.48261976 | 31.16410868 | 29.32336422 | 0.177401982 |
| homeostatic | 9dpa | 90.87608982 | 95.63536278 | 93.2557263 | 0.066264729 |
| homeostatic | 9dpa | 94.38424316 | 99.05548517 | 96.71986416 | 0.078977356 |
| homeostatic | 9dpa | 16.81031928 | 22.05553292 | 19.4329261 | 0.394329722 |
| homeostatic | 9dpa | 958.9257019 | 894.1074558 | 926.5165789 | -0.100763632 |
| homeostatic | 9dpa | 98.50884357 | 129.0075778 | 113.7582107 | 0.388540193 |
| homeostatic | 9dpa | 24.80985411 | 27.52769692 | 26.16877552 | 0.130662834 |
| homeostatic | 9dpa | 78.37533054 | 68.27759057 | 73.32646055 | -0.19724071 |
| homeostatic | 9dpa | 156.8970781 | 162.1046537 | 159.5008659 | 0.046378152 |
| homeostatic | 9dpa | 72.36055727 | 79.35657954 | 75.8585684 | 0.131568611 |
| homeostatic | 9dpa | 83.36118748 | 88.01100597 | 85.68609672 | 0.088421283 |
| homeostatic | 9dpa | 46.8956856 | 53.54587852 | 50.22078206 | 0.194735903 |
| homeostatic | 9dpa | 63.19451443 | 94.23416905 | 78.71434174 | 0.576947733 |
| homeostatic | 9dpa | 16.28728304 | 35.89781718 | 26.09255011 | 1.141539618 |
| homeostatic | 9dpa | 33.52213112 | 55.01823928 | 44.2701852 | 0.714759876 |
| homeostatic | 9dpa | 30.89338696 | 68.09698115 | 49.49518406 | 1.140041631 |
| homeostatic | 9dpa | 24.48597668 | 12.68323765 | 18.58460716 | -0.947356039 |
| homeostatic | 9dpa | 14.9945206 | 28.9030332 | 21.9487769 | 0.949291238 |
| homeostatic | 9dpa | 99.16931595 | 83.13821942 | 91.15376769 | -0.252005587 |
| homeostatic | 9dpa | 35.29037687 | 29.39531075 | 32.34284381 | -0.260667952 |
| homeostatic | 9dpa | 5775.943627 | 5926.134909 | 5851.039268 | 0.037098115 |
| homeostatic | 9dpa | 202.5963946 | 217.4737771 | 210.0350859 | 0.098428702 |
| homeostatic | 9dpa | 43.28360988 | 47.59459016 | 45.43910002 | 0.135148185 |
| homeostatic | 9dpa | 50.47376331 | 26.28144589 | 38.3776046 | -0.943491935 |
| homeostatic | 9dpa | 302.2722458 | 370.8147369 | 336.5434914 | 0.29408765 |
| homeostatic | 9dpa | 114.0919525 | 131.2054236 | 122.6486881 | 0.20130147 |
| homeostatic | 9dpa | 41.99975407 | 36.01075977 | 39.00525692 | -0.226282061 |
| homeostatic | 9dpa | 30.20457808 | 20.6381596 | 25.42136884 | -0.548228119 |
| homeostatic | 9dpa | 378.6809026 | 363.227472 | 370.9541873 | -0.059219106 |
| homeostatic | 9dpa | 126.6755967 | 95.91249077 | 111.2940437 | -0.401125245 |
| homeostatic | 9dpa | 313.1349978 | 323.2998848 | 318.2174413 | 0.049332754 |
| homeostatic | 9dpa | 54.48665242 | 66.28609616 | 60.38637429 | 0.278794594 |
| homeostatic | 9dpa | 106.4584309 | 120.5131691 | 113.4858 | 0.177666155 |
| homeostatic | 9dpa | 43.50967506 | 72.7077861 | 58.10873058 | 0.740349084 |
| homeostatic | 9dpa | 70.2649658 | 80.97265372 | 75.61880976 | 0.200245824 |
| homeostatic | 9dpa | 126.7801887 | 107.0857399 | 116.9329643 | -0.243281538 |
| homeostatic | 9dpa | 93.11519501 | 100.0724382 | 96.59381663 | 0.091793334 |
| homeostatic | 9dpa | 51.87377656 | 38.61565808 | 45.24471732 | -0.421825701 |
| homeostatic | 9dpa | 126.6997799 | 205.5503841 | 166.125082 | 0.698268229 |
| homeostatic | 9dpa | 128.5673106 | 169.9148527 | 149.2410816 | 0.40278796 |
| homeostatic | 9dpa | 2844.627984 | 2638.825716 | 2741.72685 | -0.108378551 |

| | | | | | |
|---|---|---|---|---|---|
| homeostatic | 9dpa | 21.21006384 | 18.04326498 | 19.62666441 | -0.248198398 |
| homeostatic | 9dpa | 113.7849305 | 106.6152385 | 110.2000845 | -0.092650672 |
| homeostatic | 9dpa | 46.0330123 | 51.07758305 | 48.55529767 | 0.139213564 |
| homeostatic | 9dpa | 27.68426435 | 23.35702097 | 25.52064266 | -0.232980863 |
| homeostatic | 9dpa | 343.595274 | 311.0758867 | 327.3355803 | -0.145241635 |
| homeostatic | 9dpa | 26.61706801 | 40.13128417 | 33.37417609 | 0.591490615 |
| homeostatic | 9dpa | 58.05941304 | 85.04459157 | 71.5520023 | 0.550771809 |
| homeostatic | 9dpa | 63.34385981 | 51.85605261 | 57.59995621 | -0.290148063 |
| homeostatic | 9dpa | 109.7715958 | 65.53713454 | 87.65436519 | -0.743349668 |
| homeostatic | 9dpa | 9.353924863 | 18.28967563 | 13.82180025 | 0.967189756 |
| homeostatic | 9dpa | 780.8922402 | 820.159698 | 800.5259691 | 0.069996806 |
| homeostatic | 9dpa | 1139.170512 | 1177.825933 | 1158.498222 | 0.049097865 |
| homeostatic | 9dpa | 1261.4146 | 1206.2219 | 1233.81825 | -0.063923492 |
| homeostatic | 9dpa | 30.03972927 | 22.16315833 | 26.1014438 | -0.438400467 |
| homeostatic | 9dpa | 142.8088874 | 76.18610074 | 109.497494 | -0.90666489 |
| homeostatic | 9dpa | 56.48908151 | 29.45723206 | 42.97315679 | -0.937792971 |
| homeostatic | 9dpa | 50.31301131 | 36.27208283 | 43.29254707 | -0.470662174 |
| homeostatic | 9dpa | 46.88443843 | 55.46501278 | 51.1747256 | 0.233565491 |
| homeostatic | 9dpa | 1457.835246 | 1511.701073 | 1484.768159 | 0.052734876 |
| homeostatic | 9dpa | 7699.753385 | 7879.601256 | 7789.677321 | 0.033073288 |
| homeostatic | 9dpa | 44.42568062 | 23.18296803 | 33.80432433 | -0.938111019 |
| homeostatic | 9dpa | 27.67917235 | 18.79341438 | 23.23629337 | -0.55660818 |
| homeostatic | 9dpa | 256.6720608 | 281.7562408 | 269.2141508 | 0.131661612 |
| homeostatic | 9dpa | 65.81529393 | 100.3467504 | 83.08102214 | 0.608445503 |
| homeostatic | 9dpa | 140.6481893 | 150.4907699 | 145.5694796 | 0.095944888 |
| homeostatic | 9dpa | 71.91576949 | 78.24414866 | 75.07995908 | 0.128453751 |
| homeostatic | 9dpa | 60.02916277 | 27.41137385 | 43.72026831 | -1.131222831 |
| homeostatic | 9dpa | 54.24434133 | 60.43729831 | 57.34081982 | 0.146567534 |
| homeostatic | 9dpa | 249.6983999 | 241.90165 | 245.800025 | -0.045504474 |
| homeostatic | 9dpa | 51.74956905 | 23.62414489 | 37.68685697 | -1.131148968 |
| homeostatic | 9dpa | 9444.878481 | 9829.165163 | 9637.021822 | 0.057505069 |
| homeostatic | 9dpa | 230.2891974 | 223.2621372 | 226.7756673 | -0.042945917 |
| homeostatic | 9dpa | 20.8166921 | 23.9469867 | 22.3818394 | 0.17935952 |
| homeostatic | 9dpa | 228.7381769 | 216.6010402 | 222.6696085 | -0.080777563 |
| homeostatic | 9dpa | 30.25170885 | 27.76200849 | 29.00685867 | -0.121791067 |
| homeostatic | 9dpa | 60.73048654 | 57.54350955 | 59.13699804 | -0.078585545 |
| homeostatic | 9dpa | 16.36001032 | 31.44429155 | 23.90215094 | 0.943157807 |
| homeostatic | 9dpa | 52.57694301 | 60.45093794 | 56.51394048 | 0.192738322 |
| homeostatic | 9dpa | 187.6595725 | 196.2893611 | 191.9744668 | 0.062690166 |
| homeostatic | 9dpa | 122.9077753 | 108.2515814 | 115.5796784 | -0.186555761 |
| homeostatic | 9dpa | 33.80563246 | 22.79060253 | 28.2981175 | -0.573206226 |
| homeostatic | 9dpa | 142.9279015 | 147.3783285 | 145.153115 | 0.049672721 |
| homeostatic | 9dpa | 32.70318312 | 43.28190595 | 37.99254454 | 0.406455876 |
| homeostatic | 9dpa | 51.25849498 | 30.77708377 | 41.01778937 | -0.736016869 |
| homeostatic | 9dpa | 138.7765998 | 148.8058163 | 143.791208 | 0.103701205 |

| | | | | | |
|---|---|---|---|---|---|
| homeostatic | 9dpa | 30.03763677 | 26.0946466 | 28.06614168 | -0.19479783 |
| homeostatic | 9dpa | 133.5196617 | 113.9561925 | 123.7379271 | -0.229814641 |
| homeostatic | 9dpa | 54.23621981 | 79.61306942 | 66.92464461 | 0.553994217 |
| homeostatic | 9dpa | 26.36442609 | 23.31680732 | 24.84061671 | -0.187266745 |
| homeostatic | 9dpa | 35.91390819 | 31.69703726 | 33.80547272 | -0.194374629 |
| homeostatic | 9dpa | 43.67630753 | 46.97723438 | 45.32677095 | 0.113438825 |
| homeostatic | 9dpa | 377.0018762 | 406.5289209 | 391.7653986 | 0.108177605 |
| homeostatic | 9dpa | 20.83487603 | 10.78111025 | 15.80799314 | -0.951511559 |
| homeostatic | 9dpa | 81.94572114 | 91.20928618 | 86.57750366 | 0.152459236 |
| homeostatic | 9dpa | 18.09731128 | 12.12470605 | 15.11100866 | -0.575906401 |
| homeostatic | 9dpa | 25.21196576 | 37.79569671 | 31.50383124 | 0.584183372 |
| homeostatic | 9dpa | 62.11243141 | 47.02240587 | 54.56741864 | -0.399351438 |
| homeostatic | 9dpa | 792.733451 | 831.9801908 | 812.3568209 | 0.069872885 |
| homeostatic | 9dpa | 35.62959706 | 45.9532964 | 40.79144673 | 0.365746928 |
| homeostatic | 9dpa | 55.69829619 | 121.6407805 | 88.66953832 | 1.126403378 |
| homeostatic | 9dpa | 174.7902734 | 157.8781508 | 166.3342121 | -0.148115658 |
| homeostatic | 9dpa | 197.9340632 | 211.490607 | 204.7123351 | 0.093121866 |
| homeostatic | 9dpa | 21.54018051 | 47.06212404 | 34.30115228 | 1.126949103 |
| homeostatic | 9dpa | 46.94305605 | 50.55119633 | 48.74712619 | 0.111847401 |
| homeostatic | 9dpa | 233.3241839 | 254.1349446 | 243.7295643 | 0.123465518 |
| homeostatic | 9dpa | 90.77003993 | 139.2797659 | 115.0249029 | 0.617112821 |
| homeostatic | 9dpa | 132.5410766 | 152.8135673 | 142.677322 | 0.205885629 |
| homeostatic | 9dpa | 20.67212303 | 9.449657956 | 15.06089049 | -1.128859973 |
| homeostatic | 9dpa | 50.17781426 | 37.72400027 | 43.95090727 | -0.412772965 |
| homeostatic | 9dpa | 25.65830088 | 31.01044835 | 28.33437461 | 0.267156173 |
| homeostatic | 9dpa | 48.7221896 | 46.22246857 | 47.47232909 | -0.079280766 |
| homeostatic | 9dpa | 50.2200187 | 44.85946518 | 47.53974194 | -0.171719968 |
| homeostatic | 9dpa | 88.14328437 | 103.2963788 | 95.71983158 | 0.228411548 |
| homeostatic | 9dpa | 32.50175832 | 14.88321128 | 23.6924848 | -1.126361841 |
| homeostatic | 9dpa | 86.83260215 | 83.96657613 | 85.39958914 | -0.060099649 |
| homeostatic | 9dpa | 23.29090174 | 25.7394369 | 24.51516932 | 0.153500978 |
| homeostatic | 9dpa | 9.094093617 | 19.88485109 | 14.48947235 | 1.127400715 |
| homeostatic | 9dpa | 105.1142094 | 140.4849172 | 122.7995633 | 0.419664987 |
| homeostatic | 9dpa | 41.09705597 | 38.27207812 | 39.68456704 | -0.11768825 |
| homeostatic | 9dpa | 8.054768632 | 17.60542398 | 12.83009631 | 1.127717138 |
| homeostatic | 9dpa | 22.45322062 | 36.77752787 | 29.61537425 | 0.712851918 |
| homeostatic | 9dpa | 141.2661671 | 145.6121008 | 143.4391339 | 0.053582709 |
| homeostatic | 9dpa | 20.65307178 | 34.25342817 | 27.45324997 | 0.7270186 |
| homeostatic | 9dpa | 20.52477688 | 24.45775084 | 22.49126386 | 0.246485329 |
| homeostatic | 9dpa | 521.2984858 | 498.1151437 | 509.7068147 | -0.065658302 |
| homeostatic | 9dpa | 830.8704105 | 905.073187 | 867.9717987 | 0.123337986 |
| homeostatic | 9dpa | 39.02200999 | 58.94879468 | 48.98540234 | 0.592561149 |
| homeostatic | 9dpa | 183.2670409 | 166.1515941 | 174.7093175 | -0.143360053 |
| homeostatic | 9dpa | 24.14908231 | 27.21138832 | 25.68023531 | 0.167470268 |
| homeostatic | 9dpa | 6602.013823 | 6419.027911 | 6510.520867 | -0.040312498 |

| | | | | | |
|---|---|---|---|---|---|
| homeostatic | 9dpa | 126.4485788 | 115.978277 | 121.2134279 | -0.120329044 |
| homeostatic | 9dpa | 47.03240792 | 60.23669246 | 53.63455019 | 0.35692829 |
| homeostatic | 9dpa | 12.17227402 | 20.26373582 | 16.21800492 | 0.730517549 |
| homeostatic | 9dpa | 25.22927886 | 11.575831 | 18.40255493 | -1.123583101 |
| homeostatic | 9dpa | 66.09515452 | 70.08845366 | 68.09180409 | 0.088064993 |
| homeostatic | 9dpa | 2300.270586 | 2398.328618 | 2349.299602 | 0.060873224 |
| homeostatic | 9dpa | 79.20988476 | 89.43411256 | 84.32199866 | 0.168333544 |
| homeostatic | 9dpa | 29.17739872 | 26.20611505 | 27.69175689 | -0.160104505 |
| homeostatic | 9dpa | 40.59063253 | 21.30412681 | 30.94737967 | -0.932030083 |
| homeostatic | 9dpa | 74.6498616 | 79.05569333 | 76.85277747 | 0.09420093 |
| homeostatic | 9dpa | 207.517464 | 190.0812061 | 198.7993351 | -0.128392061 |
| homeostatic | 9dpa | 17.50411895 | 23.16655574 | 20.33533734 | 0.406336125 |
| homeostatic | 9dpa | 598.9548845 | 612.415731 | 605.6853077 | 0.029031925 |
| homeostatic | 9dpa | 59.12121591 | 80.73674624 | 69.92898107 | 0.448707073 |
| homeostatic | 9dpa | 52.90569732 | 24.33286924 | 38.61928328 | -1.120627955 |
| homeostatic | 9dpa | 63.4340462 | 67.30301444 | 65.36853032 | 0.082923941 |
| homeostatic | 9dpa | 35.1037045 | 39.01523443 | 37.05946947 | 0.146168139 |
| homeostatic | 9dpa | 1142.715277 | 1183.340968 | 1163.028122 | 0.050567958 |
| homeostatic | 9dpa | 69.47948208 | 63.59164599 | 66.53556404 | -0.135685239 |
| homeostatic | 9dpa | 98.50219162 | 51.78682639 | 75.14450901 | -0.928005816 |
| homeostatic | 9dpa | 38.58200844 | 23.31868089 | 30.95034466 | -0.724987845 |
| homeostatic | 9dpa | 81.37357719 | 75.88472695 | 78.62915207 | -0.09914541 |
| homeostatic | 9dpa | 77.19146886 | 80.68418555 | 78.93782721 | 0.067417244 |
| homeostatic | 9dpa | 18.52346073 | 8.50469216 | 13.51407645 | -1.1224746 |
| homeostatic | 9dpa | 222.6864019 | 237.4731267 | 230.0797643 | 0.087289239 |
| homeostatic | 9dpa | 45.90575775 | 86.98803614 | 66.44689694 | 0.922186527 |
| homeostatic | 9dpa | 38.05635926 | 17.51282218 | 27.78459072 | -1.119898032 |
| homeostatic | 9dpa | 108.5651719 | 103.3390803 | 105.9521261 | -0.075273902 |
| homeostatic | 9dpa | 31.62112231 | 35.62300255 | 33.62206243 | 0.168449436 |
| homeostatic | 9dpa | 25.46569958 | 21.7875272 | 23.62661339 | -0.21064096 |
| homeostatic | 9dpa | 10256.37122 | 10404.0357 | 10330.20346 | 0.021083775 |
| homeostatic | 9dpa | 35.2599016 | 59.36748656 | 47.31369408 | 0.75133934 |
| homeostatic | 9dpa | 41.80256637 | 25.60993112 | 33.70624875 | -0.705092031 |
| homeostatic | 9dpa | 111.7530872 | 96.45379493 | 104.1034411 | -0.216868949 |
| homeostatic | 9dpa | 89.58701733 | 85.09047051 | 87.33874392 | -0.08555767 |
| homeostatic | 9dpa | 120.3466239 | 106.9423955 | 113.6445097 | -0.172438048 |
| homeostatic | 9dpa | 60.1417966 | 65.40501809 | 62.77340734 | 0.116286767 |
| homeostatic | 9dpa | 22.6055737 | 10.4061697 | 16.5058717 | -1.120344753 |
| homeostatic | 9dpa | 43.92094443 | 46.28702648 | 45.10398545 | 0.072432784 |
| homeostatic | 9dpa | 63.02582377 | 69.51680096 | 66.27131236 | 0.140753317 |
| homeostatic | 9dpa | 40.44272345 | 51.78098388 | 46.11185367 | 0.355955418 |
| homeostatic | 9dpa | 16.18226455 | 26.42943699 | 21.30585077 | 0.709945147 |
| homeostatic | 9dpa | 20.52274019 | 44.50144062 | 32.51209041 | 1.117533839 |
| homeostatic | 9dpa | 37.40678282 | 22.70501311 | 30.05589796 | -0.718792609 |
| homeostatic | 9dpa | 18.9683048 | 9.851523849 | 14.40991432 | -0.94392887 |

| | | | | | |
|---|---|---|---|---|---|
| homeostatic | 9dpa | 69.57575913 | 75.21798586 | 72.39687249 | 0.113420337 |
| homeostatic | 9dpa | 55.14991105 | 33.40774472 | 44.27882789 | -0.721596933 |
| homeostatic | 9dpa | 381.7152274 | 392.542667 | 387.1289472 | 0.044514106 |
| homeostatic | 9dpa | 9.181052269 | 19.93752496 | 14.55928861 | 1.11898487 |
| homeostatic | 9dpa | 77.72762006 | 88.85879663 | 83.29320834 | 0.192555289 |
| homeostatic | 9dpa | 30.89959071 | 26.2798125 | 28.5897016 | -0.241306276 |
| homeostatic | 9dpa | 6304.186853 | 6036.318794 | 6170.252824 | -0.062481533 |
| homeostatic | 9dpa | 74.39741668 | 99.55067525 | 86.97404596 | 0.419027927 |
| homeostatic | 9dpa | 196.8182939 | 151.6922597 | 174.2552768 | -0.375366339 |
| homeostatic | 9dpa | 70.68316236 | 52.54872403 | 61.6159432 | -0.425986659 |
| homeostatic | 9dpa | 93.19887316 | 71.81308077 | 82.50597696 | -0.375172276 |
| homeostatic | 9dpa | 159.5854102 | 145.3712839 | 152.478347 | -0.137139292 |
| homeostatic | 9dpa | 13.77105605 | 27.42883266 | 20.59994435 | 0.995436012 |
| homeostatic | 9dpa | 28.17493797 | 12.99327969 | 20.58410883 | -1.11629181 |
| homeostatic | 9dpa | 42.72979717 | 45.71446592 | 44.22213155 | 0.091770459 |
| homeostatic | 9dpa | 66.38763424 | 39.54019498 | 52.96391461 | -0.748163297 |
| homeostatic | 9dpa | 67.74060783 | 100.1509232 | 83.94576551 | 0.564424508 |
| homeostatic | 9dpa | 26.06003722 | 23.98500129 | 25.02251926 | -0.131473177 |
| homeostatic | 9dpa | 139.9460499 | 180.5190545 | 160.2325522 | 0.368190824 |
| homeostatic | 9dpa | 675.0920558 | 659.3221785 | 667.2071171 | -0.034782851 |
| homeostatic | 9dpa | 22.47086253 | 10.39033907 | 16.4306008 | -1.116672558 |
| homeostatic | 9dpa | 93.16740136 | 127.3526414 | 110.2600214 | 0.450433461 |
| homeostatic | 9dpa | 70.20352691 | 60.45068869 | 65.3271078 | -0.217583655 |
| homeostatic | 9dpa | 60.73393817 | 65.68547649 | 63.20970733 | 0.123542565 |
| homeostatic | 9dpa | 76.43665699 | 65.00904167 | 70.72284933 | -0.230579518 |
| homeostatic | 9dpa | 28.80180059 | 17.57065252 | 23.18622655 | -0.710984463 |
| homeostatic | 9dpa | 133.3996683 | 136.9847149 | 135.1921916 | 0.047540433 |
| homeostatic | 9dpa | 40.1413183 | 38.04435707 | 39.09283768 | -0.087137991 |
| homeostatic | 9dpa | 26.09550694 | 12.04831389 | 19.07191042 | -1.114917524 |
| homeostatic | 9dpa | 17.92835599 | 38.8086697 | 28.36851284 | 1.113866166 |
| homeostatic | 9dpa | 30.33108596 | 36.88286596 | 33.60697596 | 0.277377667 |
| homeostatic | 9dpa | 39.04637713 | 36.64710969 | 37.84674341 | -0.082065333 |
| homeostatic | 9dpa | 87.59582035 | 46.30332398 | 66.94957217 | -0.919707519 |
| homeostatic | 9dpa | 106.5334382 | 64.5384215 | 85.53592984 | -0.722260426 |
| homeostatic | 9dpa | 135.3978449 | 145.2936413 | 140.3457431 | 0.102806231 |
| homeostatic | 9dpa | 25.33549669 | 48.59999828 | 36.96774749 | 0.93957002 |
| homeostatic | 9dpa | 35.54609858 | 45.62336006 | 40.58472932 | 0.358093112 |
| homeostatic | 9dpa | 229.6610055 | 224.0711993 | 226.8661024 | -0.031222656 |
| homeostatic | 9dpa | 20.61961378 | 34.45590334 | 27.53775856 | 0.739546194 |
| homeostatic | 9dpa | 139.3526045 | 131.1564239 | 135.2545142 | -0.080590211 |
| homeostatic | 9dpa | 410.3311576 | 375.1655461 | 392.7483519 | -0.128333956 |
| homeostatic | 9dpa | 84235.70495 | 81751.82946 | 82993.76721 | -0.043152286 |
| homeostatic | 9dpa | 21.88220168 | 13.31377606 | 17.59798887 | -0.718879849 |
| homeostatic | 9dpa | 76.06727185 | 69.13575553 | 72.60151369 | -0.137388933 |
| homeostatic | 9dpa | 59.53566793 | 65.85739205 | 62.69652999 | 0.142398079 |

| | | | | | |
|---|---|---|---|---|---|
| homeostatic | 9dpa | 31.96435943 | 24.98336973 | 28.47386458 | -0.350774445 |
| homeostatic | 9dpa | 48.57772797 | 56.24486925 | 52.41129861 | 0.213365409 |
| homeostatic | 9dpa | 41.19767756 | 44.11969091 | 42.65868424 | 0.094882969 |
| homeostatic | 9dpa | 41.861901 | 46.81518179 | 44.33854139 | 0.159637415 |
| homeostatic | 9dpa | 155.745447 | 145.83145 | 150.7884485 | -0.094791218 |
| homeostatic | 9dpa | 23.59767949 | 19.37310271 | 21.4853911 | -0.280323536 |
| homeostatic | 9dpa | 56.96839351 | 84.74121229 | 70.8548029 | 0.571828007 |
| homeostatic | 9dpa | 236.8144362 | 225.6362866 | 231.2253614 | -0.071170883 |
| homeostatic | 9dpa | 39.07254989 | 36.51101875 | 37.79178432 | -0.112819088 |
| homeostatic | 9dpa | 38.13955283 | 28.92142434 | 33.53048859 | -0.400052939 |
| homeostatic | 9dpa | 44.60865675 | 39.0316442 | 41.82015047 | -0.20320218 |
| homeostatic | 9dpa | 75.27695424 | 64.52546047 | 69.90120735 | -0.221356786 |
| homeostatic | 9dpa | 124.5026276 | 106.302285 | 115.4024563 | -0.230180422 |
| homeostatic | 9dpa | 109.0013205 | 73.29138848 | 91.14635448 | -0.572763659 |
| homeostatic | 9dpa | 116.9822992 | 108.4809223 | 112.7316107 | -0.107881285 |
| homeostatic | 9dpa | 30.89338696 | 66.59428183 | 48.74383439 | 1.107856627 |
| homeostatic | 9dpa | 411.3160636 | 430.0845793 | 420.7003215 | 0.06563711 |
| homeostatic | 9dpa | 116713.7908 | 122569.9624 | 119641.8766 | 0.070633095 |
| homeostatic | 9dpa | 63.59707697 | 43.10423944 | 53.35065821 | -0.560569763 |
| homeostatic | 9dpa | 134.2004093 | 101.6445035 | 117.9224564 | -0.401288214 |
| homeostatic | 9dpa | 29.80610364 | 43.18864722 | 36.49737543 | 0.537485774 |
| homeostatic | 9dpa | 27.45137602 | 23.29817685 | 25.37477644 | -0.245118068 |
| homeostatic | 9dpa | 20.64637839 | 39.24869675 | 29.94753757 | 0.926263207 |
| homeostatic | 9dpa | 157.8302464 | 148.3438088 | 153.0870276 | -0.088738542 |
| homeostatic | 9dpa | 41.626076 | 34.70492027 | 38.16549814 | -0.262391653 |
| homeostatic | 9dpa | 68.25516801 | 47.10899864 | 57.68208333 | -0.534320462 |
| homeostatic | 9dpa | 34.10716639 | 15.82817708 | 24.96767173 | -1.107576326 |
| homeostatic | 9dpa | 141.9784714 | 153.3232053 | 147.6508383 | 0.104622564 |
| homeostatic | 9dpa | 773.9295821 | 800.1896343 | 787.0596082 | 0.048796672 |
| homeostatic | 9dpa | 173.4658512 | 146.4845781 | 159.9752146 | -0.240978101 |
| homeostatic | 9dpa | 62.06855753 | 81.83669267 | 71.9526251 | 0.399502635 |
| homeostatic | 9dpa | 140.0416713 | 133.314911 | 136.6782911 | -0.069302055 |
| homeostatic | 9dpa | 19.9517492 | 10.39462375 | 15.17318648 | -0.940844641 |
| homeostatic | 9dpa | 40.46422921 | 75.99193372 | 58.22808146 | 0.909422539 |
| homeostatic | 9dpa | 78.2542497 | 84.43281265 | 81.34353118 | 0.098566125 |
| homeostatic | 9dpa | 33.28823763 | 29.96711042 | 31.62767402 | -0.169512979 |
| homeostatic | 9dpa | 512.0136603 | 474.7380255 | 493.3758429 | -0.110446954 |
| homeostatic | 9dpa | 36.65697735 | 40.85820964 | 38.75759349 | 0.16549989 |
| homeostatic | 9dpa | 27.51225688 | 18.3778132 | 22.94503504 | -0.582051068 |
| homeostatic | 9dpa | 341.0150064 | 377.8491252 | 359.4320658 | 0.146600531 |
| homeostatic | 9dpa | 240.1447016 | 222.2444247 | 231.1945631 | -0.112671968 |
| homeostatic | 9dpa | 79.85363406 | 70.13866524 | 74.99614965 | -0.190300193 |
| homeostatic | 9dpa | 1179.302772 | 1244.29256 | 1211.797666 | 0.076865204 |
| homeostatic | 9dpa | 63.33994114 | 58.43669916 | 60.88832015 | -0.103660634 |
| homeostatic | 9dpa | 46.9490854 | 87.91886326 | 67.43397433 | 0.905003128 |

| | | | | | |
|---|---|---|---|---|---|
| homeostatic | 9dpa | 30.2457609 | 34.75698941 | 32.50137516 | 0.201285152 |
| homeostatic | 9dpa | 2810.760804 | 2686.102775 | 2748.43179 | -0.065646476 |
| homeostatic | 9dpa | 592.6153415 | 572.5878505 | 582.601596 | -0.047668253 |
| homeostatic | 9dpa | 1090.738847 | 1137.766758 | 1114.252803 | 0.062340499 |
| homeostatic | 9dpa | 27.72235424 | 44.91244218 | 36.31739821 | 0.695105533 |
| homeostatic | 9dpa | 411.4897199 | 396.1491564 | 403.8194381 | -0.053515523 |
| homeostatic | 9dpa | 210.475808 | 189.8773734 | 200.1765907 | -0.150075776 |
| homeostatic | 9dpa | 103.0073191 | 123.7272826 | 113.3673008 | 0.263620756 |
| homeostatic | 9dpa | 45.06462188 | 65.82869764 | 55.44665976 | 0.546832562 |
| homeostatic | 9dpa | 77.01191601 | 83.37663488 | 80.19427544 | 0.109383203 |
| homeostatic | 9dpa | 39.60295014 | 21.17464267 | 30.38879641 | -0.902336938 |
| homeostatic | 9dpa | 12.62795379 | 27.18901708 | 19.90848544 | 1.104697066 |
| homeostatic | 9dpa | 2273.851547 | 2351.066295 | 2312.458921 | 0.048473895 |
| homeostatic | 9dpa | 35.33090227 | 46.08133731 | 40.70611979 | 0.381506224 |
| homeostatic | 9dpa | 295.3585851 | 303.8701167 | 299.6143509 | 0.038599283 |
| homeostatic | 9dpa | 861.8811654 | 845.5452006 | 853.713183 | -0.029239588 |
| homeostatic | 9dpa | 63.05085122 | 57.95879502 | 60.50482312 | -0.131016542 |
| homeostatic | 9dpa | 32.24345534 | 17.11121145 | 24.6773334 | -0.91168707 |
| homeostatic | 9dpa | 31.30049583 | 16.49574467 | 23.89812025 | -0.924211155 |
| homeostatic | 9dpa | 48.75259358 | 58.1095632 | 53.43107839 | 0.250167903 |
| homeostatic | 9dpa | 988.4720911 | 965.2100214 | 976.8410562 | -0.034304745 |
| homeostatic | 9dpa | 187.9738182 | 204.2050693 | 196.0894437 | 0.120549461 |
| homeostatic | 9dpa | 40.96246166 | 52.18792364 | 46.57519265 | 0.35076744 |
| homeostatic | 9dpa | 291.325358 | 339.4279017 | 315.3766299 | 0.220089603 |
| homeostatic | 9dpa | 39.10118658 | 51.56324052 | 45.33221355 | 0.39816845 |
| homeostatic | 9dpa | 157.7461636 | 204.5029141 | 181.1245389 | 0.374688083 |
| homeostatic | 9dpa | 56.78386569 | 63.00772252 | 59.8957941 | 0.145054332 |
| homeostatic | 9dpa | 104.2182012 | 81.05571105 | 92.63695613 | -0.36189188 |
| homeostatic | 9dpa | 236.8492255 | 223.8769693 | 230.3630974 | -0.085048916 |
| homeostatic | 9dpa | 230.7962264 | 218.4375911 | 224.6169087 | -0.082721275 |
| homeostatic | 9dpa | 308.2084572 | 214.889123 | 261.5487901 | -0.520528247 |
| homeostatic | 9dpa | 449.0838397 | 465.4598838 | 457.2718618 | 0.056035658 |
| homeostatic | 9dpa | 1776.446833 | 1808.083251 | 1792.265042 | 0.025256106 |
| homeostatic | 9dpa | 7942.725026 | 8138.724838 | 8040.724932 | 0.035346084 |
| homeostatic | 9dpa | 54.26474523 | 79.12119334 | 66.69296929 | 0.542751997 |
| homeostatic | 9dpa | 20464.94392 | 19337.84199 | 19901.39296 | -0.081696859 |
| homeostatic | 9dpa | 60.59641901 | 51.12758199 | 55.8620005 | -0.252465293 |
| homeostatic | 9dpa | 38.72144418 | 56.86897941 | 47.7952118 | 0.552835385 |
| homeostatic | 9dpa | 47.58710871 | 43.4307902 | 45.50894946 | -0.126738766 |
| homeostatic | 9dpa | 160.2206599 | 145.0016847 | 152.6111723 | -0.148452543 |
| homeostatic | 9dpa | 24.75601094 | 35.65390015 | 30.20495554 | 0.527447106 |
| homeostatic | 9dpa | 20.40329648 | 10.75976271 | 15.5815296 | -0.921465438 |
| homeostatic | 9dpa | 80.4964069 | 93.5275148 | 87.01196085 | 0.214298521 |
| homeostatic | 9dpa | 37.81162709 | 25.89208882 | 31.85185796 | -0.546745234 |
| homeostatic | 9dpa | 36.2017526 | 39.66813303 | 37.93494282 | 0.125443481 |

| | | | | | |
|---|---|---|---|---|---|
| homeostatic | 9dpa | 214.9244487 | 253.1360881 | 234.0302684 | 0.235977575 |
| homeostatic | 9dpa | 33.3132211 | 30.23653224 | 31.77487667 | -0.131361869 |
| homeostatic | 9dpa | 60.59985004 | 51.29253963 | 55.94619484 | -0.238894842 |
| homeostatic | 9dpa | 244.4197201 | 231.1405345 | 237.7801273 | -0.083284149 |
| homeostatic | 9dpa | 70.34223945 | 65.43879878 | 67.89051912 | -0.103975774 |
| homeostatic | 9dpa | 18.5934534 | 30.68399119 | 24.63872229 | 0.721263583 |
| homeostatic | 9dpa | 66.22301058 | 69.71296075 | 67.96798566 | 0.070174792 |
| homeostatic | 9dpa | 50.09526193 | 41.65254576 | 45.87390384 | -0.264060108 |
| homeostatic | 9dpa | 610.6780957 | 590.0591538 | 600.3686247 | -0.052732252 |
| homeostatic | 9dpa | 38.41146666 | 56.52564125 | 47.46855395 | 0.559428303 |
| homeostatic | 9dpa | 29.57790769 | 26.73260926 | 28.15525847 | -0.142159273 |
| homeostatic | 9dpa | 56.25342676 | 52.53417161 | 54.39379918 | -0.108625182 |
| homeostatic | 9dpa | 45.07062023 | 21.06238986 | 33.06650505 | -1.098203041 |
| homeostatic | 9dpa | 68.1650508 | 61.62349239 | 64.89427159 | -0.142367029 |
| homeostatic | 9dpa | 28.60967445 | 53.68658295 | 41.1481287 | 0.907860415 |
| homeostatic | 9dpa | 61.22446786 | 41.94756014 | 51.586014 | -0.546253511 |
| homeostatic | 9dpa | 33.85532679 | 18.03239189 | 25.94385934 | -0.905156305 |
| homeostatic | 9dpa | 23.25583212 | 25.97675567 | 24.61629389 | 0.160612668 |
| homeostatic | 9dpa | 12.21765981 | 23.16480496 | 17.69123239 | 0.924696228 |
| homeostatic | 9dpa | 225.0886516 | 214.6182303 | 219.8534409 | -0.065364086 |
| homeostatic | 9dpa | 42.69971421 | 70.09015538 | 56.3949348 | 0.714303264 |
| homeostatic | 9dpa | 23.01400336 | 19.4956031 | 21.25480323 | -0.252042206 |
| homeostatic | 9dpa | 12.25250466 | 18.16314704 | 15.20782585 | 0.570604146 |
| homeostatic | 9dpa | 26.33304996 | 16.036006 | 21.18452798 | -0.711819349 |
| homeostatic | 9dpa | 142.1461039 | 150.0514954 | 146.0987996 | 0.082489685 |
| homeostatic | 9dpa | 1516.139409 | 1362.639913 | 1439.389661 | -0.154337802 |
| homeostatic | 9dpa | 12.51258171 | 20.71897693 | 16.61577932 | 0.728218174 |
| homeostatic | 9dpa | 48.56271643 | 51.82118635 | 50.19195139 | 0.080032095 |
| homeostatic | 9dpa | 262.2301128 | 275.758738 | 268.9944254 | 0.068859973 |
| homeostatic | 9dpa | 149.4841512 | 138.1553878 | 143.8197695 | -0.114392725 |
| homeostatic | 9dpa | 113.7359514 | 148.2631378 | 130.9995446 | 0.381828714 |
| homeostatic | 9dpa | 655.276965 | 645.3752672 | 650.3261161 | -0.026879928 |
| homeostatic | 9dpa | 209.1506584 | 244.9032446 | 227.0269515 | 0.226336936 |
| homeostatic | 9dpa | 48.99683264 | 57.48296544 | 53.23989904 | 0.234645649 |
| homeostatic | 9dpa | 93.04144965 | 81.95002798 | 87.49573882 | -0.185126662 |
| homeostatic | 9dpa | 63.44807574 | 70.80758639 | 67.12783107 | 0.160438044 |
| homeostatic | 9dpa | 413.7680607 | 389.8544115 | 401.8112361 | -0.087432636 |
| homeostatic | 9dpa | 103.9050718 | 137.8127595 | 120.8589157 | 0.407228991 |
| homeostatic | 9dpa | 53.54633492 | 60.69407727 | 57.12020609 | 0.181464977 |
| homeostatic | 9dpa | 237.6591033 | 225.6440367 | 231.65157 | -0.071520788 |
| homeostatic | 9dpa | 38.22200838 | 44.24299843 | 41.23250341 | 0.213339127 |
| homeostatic | 9dpa | 124.8749675 | 138.9570356 | 131.9160015 | 0.158184588 |
| homeostatic | 9dpa | 55.84127818 | 50.28552124 | 53.06339971 | -0.15063086 |
| homeostatic | 9dpa | 186.6693711 | 178.1888554 | 182.4291133 | -0.064121524 |
| homeostatic | 9dpa | 35.11345449 | 38.63387834 | 36.87366642 | 0.138396299 |

| | | | | | |
|---|---|---|---|---|---|
| homeostatic | 9dpa | 197.175729 | 189.2054844 | 193.1906067 | -0.058703928 |
| homeostatic | 9dpa | 83.80230616 | 55.98974233 | 69.89602424 | -0.583162409 |
| homeostatic | 9dpa | 34.18309904 | 37.79356642 | 35.98833273 | 0.150854237 |
| homeostatic | 9dpa | 75.6630677 | 57.05906886 | 66.36106828 | -0.408210134 |
| homeostatic | 9dpa | 924.5481415 | 884.3906475 | 904.4693945 | -0.065274692 |
| homeostatic | 9dpa | 22.3629391 | 15.45049993 | 18.90671951 | -0.53452194 |
| homeostatic | 9dpa | 25.03923346 | 46.66510701 | 35.85217023 | 0.898996404 |
| homeostatic | 9dpa | 922.2249811 | 961.0293617 | 941.6271714 | 0.060985042 |
| homeostatic | 9dpa | 797.1829215 | 764.0125423 | 780.5977319 | -0.061541954 |
| homeostatic | 9dpa | 26.38084451 | 23.26440733 | 24.82262592 | -0.181216965 |
| homeostatic | 9dpa | 292.3956389 | 317.2927763 | 304.8442076 | 0.117010549 |
| homeostatic | 9dpa | 231.5436798 | 124.2567355 | 177.9002076 | -0.898098826 |
| homeostatic | 9dpa | 367.7553336 | 357.4206424 | 362.587988 | -0.042251054 |
| homeostatic | 9dpa | 22.86125491 | 25.934728 | 24.39799145 | 0.181040401 |
| homeostatic | 9dpa | 66.42426142 | 61.16532487 | 63.79479314 | -0.127189178 |
| homeostatic | 9dpa | 1962.038781 | 1902.884058 | 1932.461419 | -0.044321293 |
| homeostatic | 9dpa | 114.2024594 | 69.11519489 | 91.65882714 | -0.724933039 |
| homeostatic | 9dpa | 27.58580701 | 14.68599072 | 21.13589886 | -0.907095219 |
| homeostatic | 9dpa | 72.81637149 | 44.03775643 | 58.42706396 | -0.726071443 |
| homeostatic | 9dpa | 49.38891659 | 56.21657034 | 52.80274346 | 0.186831659 |
| homeostatic | 9dpa | 172.8660425 | 176.0324154 | 174.4492289 | 0.037704262 |
| homeostatic | 9dpa | 304.0009384 | 314.2377196 | 309.119329 | 0.043646211 |
| homeostatic | 9dpa | 49.4198075 | 53.37069126 | 51.39524938 | 0.112386654 |
| homeostatic | 9dpa | 103.1208018 | 110.7529846 | 106.9368932 | 0.103068174 |
| homeostatic | 9dpa | 24.68193112 | 11.575831 | 18.12888106 | -1.092263224 |
| homeostatic | 9dpa | 76.49726239 | 47.02788458 | 61.76257349 | -0.700807331 |
| homeostatic | 9dpa | 7.666971945 | 16.3716324 | 12.01930218 | 1.093846723 |
| homeostatic | 9dpa | 21.65077993 | 27.76773969 | 24.70925981 | 0.355063105 |
| homeostatic | 9dpa | 42.42540547 | 47.36773002 | 44.89656774 | 0.153219805 |
| homeostatic | 9dpa | 19.05583792 | 35.70645229 | 27.38114511 | 0.905662964 |
| homeostatic | 9dpa | 138.4172714 | 74.84073935 | 106.6290054 | -0.887809645 |
| homeostatic | 9dpa | 15.45129027 | 25.4189237 | 20.43510699 | 0.719083835 |
| homeostatic | 9dpa | 21.15594096 | 9.922140854 | 15.53904091 | -1.092249222 |
| homeostatic | 9dpa | 99.39944484 | 91.5327797 | 95.46611227 | -0.117079102 |
| homeostatic | 9dpa | 29.62835986 | 20.79044461 | 25.20940224 | -0.509761869 |
| homeostatic | 9dpa | 143.0960688 | 132.5178584 | 137.8069636 | -0.111594408 |
| homeostatic | 9dpa | 461.2658296 | 476.1357245 | 468.700777 | 0.042009302 |
| homeostatic | 9dpa | 20.55615657 | 9.644742649 | 15.10044961 | -1.092056165 |
| homeostatic | 9dpa | 24.64984956 | 31.95401174 | 28.30193065 | 0.376604034 |
| homeostatic | 9dpa | 74.81075124 | 68.10928143 | 71.46001633 | -0.131917632 |
| homeostatic | 9dpa | 36.64976288 | 54.53261429 | 45.59118858 | 0.57344186 |
| homeostatic | 9dpa | 17.12623792 | 8.032209262 | 12.57922359 | -1.092227135 |
| homeostatic | 9dpa | 17.67700386 | 20.96685741 | 19.32193063 | 0.245632754 |
| homeostatic | 9dpa | 2010.938804 | 1925.109332 | 1968.024068 | -0.063163378 |
| homeostatic | 9dpa | 374.0262908 | 386.7781739 | 380.4022323 | 0.048267458 |

| | | | | | |
|---|---|---|---|---|---|
| homeostatic | 9dpa | 29.50636291 | 27.03301352 | 28.26968822 | -0.138945977 |
| homeostatic | 9dpa | 901.1764386 | 942.4957435 | 921.8360911 | 0.063315651 |
| homeostatic | 9dpa | 342.2421857 | 323.2775323 | 332.759859 | -0.085471587 |
| homeostatic | 9dpa | 97.38075365 | 84.21360592 | 90.79717979 | -0.206303001 |
| homeostatic | 9dpa | 39.16133664 | 34.84234895 | 37.0018428 | -0.15735978 |
| homeostatic | 9dpa | 17530.81695 | 16900.73773 | 17215.77734 | -0.052688533 |
| homeostatic | 9dpa | 745.5596397 | 720.6297931 | 733.0947164 | -0.047051202 |
| homeostatic | 9dpa | 85.94352873 | 113.7881388 | 99.86583375 | 0.403810087 |
| homeostatic | 9dpa | 26.14113629 | 12.28455534 | 19.21284581 | -1.0890708 |
| homeostatic | 9dpa | 27.27955047 | 40.11978328 | 33.69966688 | 0.555583655 |
| homeostatic | 9dpa | 38.85629711 | 36.06850916 | 37.46240313 | -0.115872675 |
| homeostatic | 9dpa | 34.85025521 | 41.36040966 | 38.10533244 | 0.250193619 |
| homeostatic | 9dpa | 325.744216 | 297.9537433 | 311.8489796 | -0.129707194 |
| homeostatic | 9dpa | 13.63247155 | 25.45296664 | 19.54271909 | 0.902383412 |
| homeostatic | 9dpa | 35.41219551 | 57.73531535 | 46.57375543 | 0.704852695 |
| homeostatic | 9dpa | 58.2799332 | 54.59676121 | 56.43834721 | -0.096362875 |
| homeostatic | 9dpa | 22.99151096 | 18.3588956 | 20.67520328 | -0.33001493 |
| homeostatic | 9dpa | 530.5584517 | 490.281896 | 510.4201739 | -0.112697371 |
| homeostatic | 9dpa | 310.8247983 | 224.744254 | 267.7845262 | -0.468321503 |
| homeostatic | 9dpa | 61.07924772 | 46.81542849 | 53.94733811 | -0.381508608 |
| homeostatic | 9dpa | 245.7321388 | 237.6742563 | 241.7031976 | -0.052231271 |
| homeostatic | 9dpa | 10.44031522 | 19.98329253 | 15.21180387 | 0.933510696 |
| homeostatic | 9dpa | 54.35983264 | 63.17722112 | 58.76852688 | 0.223826743 |
| homeostatic | 9dpa | 42.15926009 | 46.50861123 | 44.33393566 | 0.138863954 |
| homeostatic | 9dpa | 743.7612888 | 676.1292071 | 709.9452479 | -0.138228312 |
| homeostatic | 9dpa | 108.9930229 | 151.9381531 | 130.465588 | 0.478253871 |
| homeostatic | 9dpa | 417.9469099 | 582.2942457 | 500.1205778 | 0.478413639 |
| homeostatic | 9dpa | 43.08894387 | 46.26585533 | 44.6773996 | 0.107354474 |
| homeostatic | 9dpa | 152.9227179 | 83.04649815 | 117.984608 | -0.881125468 |
| homeostatic | 9dpa | 14.76330172 | 27.49050811 | 21.12690492 | 0.898231647 |
| homeostatic | 9dpa | 171.4866788 | 150.4851243 | 160.9859016 | -0.186323095 |
| homeostatic | 9dpa | 37.3938022 | 43.22411579 | 40.308959 | 0.204625273 |
| homeostatic | 9dpa | 68.48051588 | 74.85589662 | 71.66820625 | 0.135056561 |
| homeostatic | 9dpa | 30.28198961 | 27.71569644 | 28.99884303 | -0.114617716 |
| homeostatic | 9dpa | 47.5323881 | 42.73098812 | 45.13168811 | -0.164208277 |
| homeostatic | 9dpa | 670.1094585 | 656.5999866 | 663.3547226 | -0.030121868 |
| homeostatic | 9dpa | 598.5139137 | 642.385905 | 620.4499093 | 0.103926527 |
| homeostatic | 9dpa | 30.34010122 | 32.50327071 | 31.42168596 | 0.097747047 |
| homeostatic | 9dpa | 40.24387632 | 58.60365953 | 49.42376792 | 0.541184762 |
| homeostatic | 9dpa | 30.87826892 | 49.75163713 | 40.31495302 | 0.688529918 |
| homeostatic | 9dpa | 22.5456928 | 27.81758813 | 25.18164046 | 0.303270673 |
| homeostatic | 9dpa | 27.27681837 | 14.65403917 | 20.96542877 | -0.894942421 |
| homeostatic | 9dpa | 27.6584052 | 14.70733825 | 21.18287173 | -0.909539771 |
| homeostatic | 9dpa | 30.51961734 | 25.70051092 | 28.11006413 | -0.251708198 |
| homeostatic | 9dpa | 132.5952028 | 102.4437576 | 117.5194802 | -0.372170883 |

| | | | | | |
|---|---|---|---|---|---|
| homeostatic | 9dpa | 62.12084135 | 58.7551794 | 60.43801037 | -0.076118266 |
| homeostatic | 9dpa | 606.1623793 | 590.2505072 | 598.2064432 | -0.037084847 |
| homeostatic | 9dpa | 153.4056431 | 119.0180768 | 136.2118599 | -0.365510637 |
| homeostatic | 9dpa | 56.31521084 | 46.65637192 | 51.48579138 | -0.27149606 |
| homeostatic | 9dpa | 58.08637482 | 65.46876967 | 61.77757225 | 0.172280781 |
| homeostatic | 9dpa | 114.74954 | 87.02647892 | 100.8880095 | -0.399028908 |
| homeostatic | 9dpa | 36.78900835 | 32.95824305 | 34.8736257 | -0.149243359 |
| homeostatic | 9dpa | 19.6201377 | 25.66820005 | 22.64416887 | 0.387822035 |
| homeostatic | 9dpa | 7.794937386 | 16.5477735 | 12.17135544 | 1.085054286 |
| homeostatic | 9dpa | 23.35795089 | 38.30077666 | 30.82936378 | 0.714103224 |
| homeostatic | 9dpa | 42.41244393 | 35.79092697 | 39.10168545 | -0.243377113 |
| homeostatic | 9dpa | 50.15082318 | 45.18722641 | 47.66902479 | -0.159378846 |
| homeostatic | 9dpa | 24.1635763 | 28.19869057 | 26.18113343 | 0.224263367 |
| homeostatic | 9dpa | 18.52229971 | 23.11012102 | 20.81621037 | 0.316739632 |
| homeostatic | 9dpa | 138.9018104 | 65.71414368 | 102.3079771 | -1.079655803 |
| homeostatic | 9dpa | 17.64166348 | 28.44470583 | 23.04318465 | 0.690409866 |
| homeostatic | 9dpa | 419.7370701 | 432.6323077 | 426.1846889 | 0.038925841 |
| homeostatic | 9dpa | 708.6237185 | 688.4348452 | 698.5292818 | -0.038541547 |
| homeostatic | 9dpa | 126.1073157 | 85.57618669 | 105.8417512 | -0.55984266 |
| homeostatic | 9dpa | 73.8017882 | 77.33871924 | 75.57025372 | 0.057541832 |
| homeostatic | 9dpa | 20.19955651 | 24.35229307 | 22.27592479 | 0.274103924 |
| homeostatic | 9dpa | 516.4031922 | 535.9205012 | 526.1618467 | 0.056343812 |
| homeostatic | 9dpa | 2643.529659 | 2741.743232 | 2692.636445 | 0.052909282 |
| homeostatic | 9dpa | 63.43183123 | 47.39242054 | 55.41212588 | -0.421213745 |
| homeostatic | 9dpa | 129.6308331 | 150.0295108 | 139.8301719 | 0.210910239 |
| homeostatic | 9dpa | 879.2206713 | 1016.479232 | 947.8499518 | 0.208889188 |
| homeostatic | 9dpa | 90.13212131 | 101.8532229 | 95.99267213 | 0.178433857 |
| homeostatic | 9dpa | 30.56343347 | 27.99088694 | 29.27716021 | -0.126988189 |
| homeostatic | 9dpa | 571.8038534 | 539.0358075 | 555.4198305 | -0.085318264 |
| homeostatic | 9dpa | 26.47128346 | 12.52079679 | 19.49604013 | -1.080027747 |
| homeostatic | 9dpa | 43.71774873 | 62.89381537 | 53.30578205 | 0.524675066 |
| homeostatic | 9dpa | 73.75648442 | 96.52651801 | 85.14150121 | 0.38887534 |
| homeostatic | 9dpa | 150.0761007 | 170.0906709 | 160.0833858 | 0.179113325 |
| homeostatic | 9dpa | 55.08892353 | 66.02444771 | 60.55668562 | 0.26077388 |
| homeostatic | 9dpa | 730.8198299 | 747.8827711 | 739.3513005 | 0.032790326 |
| homeostatic | 9dpa | 26.13912979 | 29.08677465 | 27.61295222 | 0.171448967 |
| homeostatic | 9dpa | 41.76067297 | 28.59895396 | 35.17981346 | -0.547498718 |
| homeostatic | 9dpa | 259.3212764 | 267.0739504 | 263.1976134 | 0.038412612 |
| homeostatic | 9dpa | 56.751991 | 35.00798756 | 45.87998928 | -0.695386874 |
| homeostatic | 9dpa | 226.236764 | 237.4599197 | 231.8483419 | 0.065751204 |
| homeostatic | 9dpa | 80.57052368 | 120.4561688 | 100.5133462 | 0.579896106 |
| homeostatic | 9dpa | 30.49581438 | 33.74033724 | 32.11807581 | 0.131106938 |
| homeostatic | 9dpa | 53.04841657 | 45.0015954 | 49.02500599 | -0.241357153 |
| homeostatic | 9dpa | 34.91348024 | 26.72599597 | 30.81973811 | -0.385092547 |
| homeostatic | 9dpa | 30.91391138 | 57.12062754 | 44.01726946 | 0.885178711 |

| | | | | | |
|---|---|---|---|---|---|
| homeostatic | 9dpa | 138.7839829 | 133.1638744 | 135.9739286 | -0.055046369 |
| homeostatic | 9dpa | 93.94860246 | 106.1022169 | 100.0254097 | 0.170511429 |
| homeostatic | 9dpa | 42.52067679 | 45.92039204 | 44.22053441 | 0.103712687 |
| homeostatic | 9dpa | 9.24546617 | 19.55115738 | 14.39831177 | 1.077962731 |
| homeostatic | 9dpa | 40.10221073 | 19.03567628 | 29.5689435 | -1.075394594 |
| homeostatic | 9dpa | 144.0731831 | 98.15536389 | 121.1142735 | -0.553544446 |
| homeostatic | 9dpa | 11.62510872 | 22.00240629 | 16.81375751 | 0.921207838 |
| homeostatic | 9dpa | 11.9840486 | 19.4464516 | 15.7152501 | 0.699473302 |
| homeostatic | 9dpa | 371.2738537 | 356.219188 | 363.7465209 | -0.062869523 |
| homeostatic | 9dpa | 22.54991749 | 47.52703214 | 35.03847481 | 1.074630169 |
| homeostatic | 9dpa | 322.1590922 | 332.090016 | 327.1245541 | 0.048032563 |
| homeostatic | 9dpa | 51.17589578 | 60.84827333 | 56.01208455 | 0.252397399 |
| homeostatic | 9dpa | 60.06446472 | 52.12661823 | 56.09554147 | -0.210068739 |
| homeostatic | 9dpa | 16.74821806 | 21.91247842 | 19.33034824 | 0.39134151 |
| homeostatic | 9dpa | 43.14692501 | 63.16214786 | 53.15453643 | 0.550218701 |
| homeostatic | 9dpa | 75.83713341 | 111.780547 | 93.80884018 | 0.559666256 |
| homeostatic | 9dpa | 233.0503029 | 245.1272916 | 239.0887972 | 0.07335949 |
| homeostatic | 9dpa | 82.56112035 | 95.03846197 | 88.79979116 | 0.200702276 |
| homeostatic | 9dpa | 25.15131387 | 30.41945325 | 27.78538356 | 0.275668353 |
| homeostatic | 9dpa | 65.75757541 | 87.14487726 | 76.45122634 | 0.404973246 |
| homeostatic | 9dpa | 126.4882805 | 60.15273705 | 93.32050876 | -1.072394916 |
| homeostatic | 9dpa | 24.9479992 | 21.39666577 | 23.17233248 | -0.218172981 |
| homeostatic | 9dpa | 29.90059742 | 15.97842213 | 22.93950978 | -0.90482963 |
| homeostatic | 9dpa | 649.8990084 | 677.1002348 | 663.4996216 | 0.057345744 |
| homeostatic | 9dpa | 120.2942608 | 116.5200652 | 118.407163 | -0.057956361 |
| homeostatic | 9dpa | 21.35417459 | 31.29951812 | 26.32684635 | 0.550286459 |
| homeostatic | 9dpa | 25.63369295 | 37.24062681 | 31.43715988 | 0.538088452 |
| homeostatic | 9dpa | 13.31204769 | 28.00484441 | 20.65844605 | 1.074171528 |
| homeostatic | 9dpa | 32.72156605 | 29.78289339 | 31.25222972 | -0.152037267 |
| homeostatic | 9dpa | 24.35391089 | 44.98814824 | 34.67102956 | 0.884202718 |
| homeostatic | 9dpa | 112.9080162 | 122.6059771 | 117.7569967 | 0.12258515 |
| homeostatic | 9dpa | 21.96751819 | 15.31598282 | 18.64175051 | -0.520521287 |
| homeostatic | 9dpa | 167.851653 | 159.0384901 | 163.4450715 | -0.073152592 |
| homeostatic | 9dpa | 40.01405844 | 64.22085443 | 52.11745644 | 0.682957438 |
| homeostatic | 9dpa | 26.33109421 | 34.46593616 | 30.39851518 | 0.384902128 |
| homeostatic | 9dpa | 75.72401419 | 82.96542644 | 79.34472031 | 0.130478671 |
| homeostatic | 9dpa | 50.25314095 | 46.58713313 | 48.42013704 | -0.106722476 |
| homeostatic | 9dpa | 35.01424125 | 40.63083768 | 37.82253946 | 0.210254391 |
| homeostatic | 9dpa | 63.54395309 | 30.23890546 | 46.89142927 | -1.071428087 |
| homeostatic | 9dpa | 702.1997823 | 777.9363982 | 740.0680902 | 0.148133121 |
| homeostatic | 9dpa | 23.06118471 | 18.16474901 | 20.61296686 | -0.353897291 |
| homeostatic | 9dpa | 47.76131177 | 37.37833938 | 42.56982557 | -0.352228156 |
| homeostatic | 9dpa | 33.85458263 | 37.26787823 | 35.56123043 | 0.126655023 |
| homeostatic | 9dpa | 41.55629576 | 66.85882451 | 54.20756014 | 0.685649032 |
| homeostatic | 9dpa | 45.62704764 | 74.41281201 | 60.01992982 | 0.706557213 |

| | | | | | |
|---|---|---|---|---|---|
| homeostatic | 9dpa | 23.77650921 | 33.93221345 | 28.85436133 | 0.511932283 |
| homeostatic | 9dpa | 49.74589719 | 80.70157948 | 65.22373834 | 0.698525456 |
| homeostatic | 9dpa | 31.36815995 | 35.70878861 | 33.53847428 | 0.185414763 |
| homeostatic | 9dpa | 33.51553759 | 25.64856486 | 29.58205123 | -0.385454263 |
| homeostatic | 9dpa | 104.7573785 | 117.2402415 | 110.99881 | 0.160879207 |
| homeostatic | 9dpa | 34.40157503 | 30.13713468 | 32.26935485 | -0.193624266 |
| homeostatic | 9dpa | 142.946696 | 191.1252485 | 167.0359723 | 0.418378717 |
| homeostatic | 9dpa | 121.1616018 | 130.7164161 | 125.9390089 | 0.103418776 |
| homeostatic | 9dpa | 14.87124617 | 21.31982151 | 18.09553384 | 0.518183925 |
| homeostatic | 9dpa | 27.27240795 | 21.54696389 | 24.40968592 | -0.335173706 |
| homeostatic | 9dpa | 454.5086482 | 481.1476322 | 467.8281402 | 0.083652853 |
| homeostatic | 9dpa | 29.88742336 | 25.98767429 | 27.93754882 | -0.202981861 |
| homeostatic | 9dpa | 51.26150673 | 47.44715495 | 49.35433084 | -0.109008447 |
| homeostatic | 9dpa | 21.87341996 | 45.96427716 | 33.91884856 | 1.06968739 |
| homeostatic | 9dpa | 2687.594126 | 2594.943364 | 2641.268745 | -0.050313256 |
| homeostatic | 9dpa | 48.98581848 | 62.54969645 | 55.76775746 | 0.352543741 |
| homeostatic | 9dpa | 142.5206785 | 154.093021 | 148.3068498 | 0.110850503 |
| homeostatic | 9dpa | 26.93660484 | 39.0656054 | 33.00110512 | 0.536201565 |
| homeostatic | 9dpa | 265.0652623 | 272.3560985 | 268.7106804 | 0.04472977 |
| homeostatic | 9dpa | 81.66229888 | 100.1097963 | 90.88604758 | 0.293222877 |
| homeostatic | 9dpa | 218.5004447 | 205.7897855 | 212.1451151 | -0.086262555 |
| homeostatic | 9dpa | 47.60399352 | 44.79093862 | 46.19746607 | -0.08396073 |
| homeostatic | 9dpa | 53.86373649 | 37.32097885 | 45.59235767 | -0.528013603 |
| homeostatic | 9dpa | 37.4272768 | 32.3652543 | 34.89626555 | -0.221415054 |
| homeostatic | 9dpa | 48.09313275 | 37.32092973 | 42.70703124 | -0.36384602 |
| homeostatic | 9dpa | 34780.28485 | 33460.17468 | 34120.22976 | -0.055768136 |
| homeostatic | 9dpa | 13.24102141 | 17.54153429 | 15.39127785 | 0.407241001 |
| homeostatic | 9dpa | 23.14760885 | 18.03626777 | 20.59193831 | -0.354775673 |
| homeostatic | 9dpa | 20.58181583 | 35.30400106 | 27.94290844 | 0.780387257 |
| homeostatic | 9dpa | 22.3707025 | 33.13283506 | 27.75176878 | 0.566652018 |
| homeostatic | 9dpa | 38.42665021 | 49.6267664 | 44.0267083 | 0.371601865 |
| homeostatic | 9dpa | 9.152032789 | 19.19055402 | 14.1712934 | 1.070550323 |
| homeostatic | 9dpa | 2069.144635 | 2142.558903 | 2105.851769 | 0.049714682 |
| homeostatic | 9dpa | 61.79068757 | 33.56799306 | 47.67934031 | -0.879245747 |
| homeostatic | 9dpa | 32.12679247 | 38.45099865 | 35.28889556 | 0.260481754 |
| homeostatic | 9dpa | 316.1037696 | 305.708293 | 310.9060313 | -0.045746628 |
| homeostatic | 9dpa | 105.1529899 | 91.64849475 | 98.40074231 | -0.19838835 |
| homeostatic | 9dpa | 13.58938202 | 28.47215288 | 21.03076745 | 1.06844791 |
| homeostatic | 9dpa | 64.21559193 | 55.26776139 | 59.74167666 | -0.216187373 |
| homeostatic | 9dpa | 91.60289069 | 63.55521146 | 77.57905107 | -0.526636919 |
| homeostatic | 9dpa | 16384.31313 | 11076.5945 | 13730.45382 | -0.564823762 |
| homeostatic | 9dpa | 51.31397305 | 47.20452639 | 49.25924972 | -0.125923336 |
| homeostatic | 9dpa | 40.112243 | 24.99612332 | 32.55418316 | -0.683732785 |
| homeostatic | 9dpa | 49.78883553 | 43.26439834 | 46.52661694 | -0.211192566 |
| homeostatic | 9dpa | 57.92154226 | 84.65944053 | 71.29049139 | 0.547262385 |

| | | | | | |
|---|---|---|---|---|---|
| homeostatic | 9dpa | 23.04154379 | 37.2288071 | 30.13517545 | 0.692857027 |
| homeostatic | 9dpa | 77.51726517 | 93.2832844 | 85.40027479 | 0.26777315 |
| homeostatic | 9dpa | 2106.97023 | 2144.585708 | 2125.777969 | 0.02618184 |
| homeostatic | 9dpa | 263.2098369 | 274.3580768 | 268.7839568 | 0.063186335 |
| homeostatic | 9dpa | 2300.214462 | 2225.780269 | 2262.997366 | -0.046742397 |
| homeostatic | 9dpa | 308.4569524 | 316.2598228 | 312.3583876 | 0.041932319 |
| homeostatic | 9dpa | 44.07601588 | 50.81965274 | 47.44783431 | 0.214526076 |
| homeostatic | 9dpa | 31598.9596 | 29825.68444 | 30712.32202 | -0.083351955 |
| homeostatic | 9dpa | 244.607158 | 210.3244233 | 227.4657906 | -0.21755977 |
| homeostatic | 9dpa | 86.53969624 | 73.02867485 | 79.78418555 | -0.243450539 |
| homeostatic | 9dpa | 6898.786736 | 6727.941363 | 6813.364049 | -0.036134744 |
| homeostatic | 9dpa | 65.81697802 | 69.67634061 | 67.74665931 | 0.078161504 |
| homeostatic | 9dpa | 52.19435907 | 60.68692974 | 56.4406444 | 0.213776131 |
| homeostatic | 9dpa | 42.65304395 | 36.48927217 | 39.57115806 | -0.226303041 |
| homeostatic | 9dpa | 196.7398256 | 188.1991519 | 192.4694888 | -0.067463325 |
| homeostatic | 9dpa | 26.57831385 | 38.50808616 | 32.5432 | 0.534270273 |
| homeostatic | 9dpa | 20.00060853 | 41.8669545 | 30.93378152 | 1.065339336 |
| homeostatic | 9dpa | 48.24986405 | 41.51454148 | 44.88220276 | -0.214245 |
| homeostatic | 9dpa | 132.2499821 | 120.1071396 | 126.1785608 | -0.136008618 |
| homeostatic | 9dpa | 77.46726744 | 99.48416952 | 88.47571848 | 0.35976698 |
| homeostatic | 9dpa | 33.789014 | 18.35387845 | 26.07144622 | -0.879480559 |
| homeostatic | 9dpa | 210.6466539 | 292.8377704 | 251.7422122 | 0.47504561 |
| homeostatic | 9dpa | 67.37052173 | 109.5261638 | 88.44834279 | 0.700992611 |
| homeostatic | 9dpa | 219.0807974 | 233.1931847 | 226.136991 | 0.089403771 |
| homeostatic | 9dpa | 44.9519893 | 50.30617154 | 47.62908042 | 0.150876569 |
| homeostatic | 9dpa | 35.7361132 | 33.69954021 | 34.71782671 | -0.093955401 |
| homeostatic | 9dpa | 94.43587826 | 86.87032021 | 90.65309923 | -0.123952604 |
| homeostatic | 9dpa | 139.4110897 | 100.3837076 | 119.8973986 | -0.474848834 |
| homeostatic | 9dpa | 38.84515937 | 71.55200824 | 55.19858381 | 0.88084719 |
| homeostatic | 9dpa | 84.39908504 | 91.01905791 | 87.70907147 | 0.102190112 |
| homeostatic | 9dpa | 82.6228164 | 88.87089259 | 85.74685449 | 0.095355722 |
| homeostatic | 9dpa | 32.2518983 | 34.52623951 | 33.38906891 | 0.11399349 |
| homeostatic | 9dpa | 44.21362105 | 30.06826468 | 37.14094286 | -0.552452962 |
| homeostatic | 9dpa | 42.83571846 | 32.23703019 | 37.53637433 | -0.411502964 |
| homeostatic | 9dpa | 25.27635817 | 40.54963565 | 32.91299691 | 0.682381852 |
| homeostatic | 9dpa | 42.51023258 | 62.34098938 | 52.42561098 | 0.551581283 |
| homeostatic | 9dpa | 91.78609636 | 94.9504545 | 93.36827543 | 0.05800207 |
| homeostatic | 9dpa | 15.33394389 | 32.07972015 | 23.70683202 | 1.063613717 |
| homeostatic | 9dpa | 58.35748881 | 36.33127368 | 47.34438124 | -0.682751077 |
| homeostatic | 9dpa | 8.320029809 | 17.38517525 | 12.85260253 | 1.065472697 |
| homeostatic | 9dpa | 75.18397846 | 68.23686285 | 71.71042066 | -0.128968795 |
| homeostatic | 9dpa | 120.5284463 | 116.1234037 | 118.325925 | -0.052520016 |
| homeostatic | 9dpa | 14.20644802 | 29.71531483 | 21.96088142 | 1.06324411 |
| homeostatic | 9dpa | 76.13477691 | 68.14994365 | 72.14236028 | -0.165103363 |
| homeostatic | 9dpa | 4894.366337 | 5027.347877 | 4960.857107 | 0.038671544 |

| | | | | | |
|---|---|---|---|---|---|
| homeostatic | 9dpa | 65.49582514 | 69.54007838 | 67.51795176 | 0.080625566 |
| homeostatic | 9dpa | 36227.57033 | 35498.0967 | 35862.83351 | -0.029284446 |
| homeostatic | 9dpa | 11.64804173 | 24.32535608 | 17.98669891 | 1.063121744 |
| homeostatic | 9dpa | 30.22341356 | 21.23848623 | 25.73094989 | -0.508511762 |
| homeostatic | 9dpa | 59.12456681 | 51.55287427 | 55.33872054 | -0.195429493 |
| homeostatic | 9dpa | 269.7217103 | 282.6747166 | 276.1982135 | 0.070123743 |
| homeostatic | 9dpa | 44.65656381 | 35.39456998 | 40.02556689 | -0.331054354 |
| homeostatic | 9dpa | 75.29619265 | 51.86393348 | 63.58006307 | -0.536975263 |
| homeostatic | 9dpa | 50.15610862 | 35.10224054 | 42.62917458 | -0.513243785 |
| homeostatic | 9dpa | 88.21353789 | 82.84908076 | 85.53130933 | -0.097902699 |
| homeostatic | 9dpa | 123.6676931 | 95.23238832 | 109.4500407 | -0.377397753 |
| homeostatic | 9dpa | 262.1836161 | 203.2290449 | 232.7063305 | -0.367676686 |
| homeostatic | 9dpa | 59.8813867 | 54.94714434 | 57.41426552 | -0.136344734 |
| homeostatic | 9dpa | 211.1541628 | 229.9089357 | 220.5315492 | 0.119498813 |
| homeostatic | 9dpa | 82.08982576 | 77.32807193 | 79.70894884 | -0.081118101 |
| homeostatic | 9dpa | 57.48383437 | 61.28946401 | 59.38664919 | 0.082551486 |
| homeostatic | 9dpa | 76.24087571 | 59.47104299 | 67.85595935 | -0.356529946 |
| homeostatic | 9dpa | 217.9484039 | 197.2291158 | 207.5887599 | -0.142707908 |
| homeostatic | 9dpa | 28.46609791 | 26.58239304 | 27.52424548 | -0.102454663 |
| homeostatic | 9dpa | 30.14314507 | 23.9640698 | 27.05360743 | -0.329388234 |
| homeostatic | 9dpa | 40.22235479 | 27.25301725 | 33.73768602 | -0.56060118 |
| homeostatic | 9dpa | 28.36932275 | 15.33839508 | 21.85385892 | -0.888721609 |
| homeostatic | 9dpa | 28.05304217 | 23.85988598 | 25.95646407 | -0.237623263 |
| homeostatic | 9dpa | 56.80111773 | 49.66302893 | 53.23207333 | -0.188606534 |
| homeostatic | 9dpa | 57.95011065 | 53.97407768 | 55.96209417 | -0.10103458 |
| homeostatic | 9dpa | 18.27266906 | 33.53370512 | 25.90318709 | 0.877799273 |
| homeostatic | 9dpa | 34.01238765 | 43.38844722 | 38.70041743 | 0.354063131 |
| homeostatic | 9dpa | 255.5760526 | 261.5760813 | 258.5760669 | 0.030942572 |
| homeostatic | 9dpa | 48.86405313 | 37.69892913 | 43.28149113 | -0.37854138 |
| homeostatic | 9dpa | 169.2161922 | 158.2665168 | 163.7413545 | -0.094909937 |
| homeostatic | 9dpa | 67.67920671 | 75.63658165 | 71.65789418 | 0.155569808 |
| homeostatic | 9dpa | 46.71352836 | 22.44293764 | 34.578233 | -1.057514325 |
| homeostatic | 9dpa | 108.6272524 | 52.23758545 | 80.43241891 | -1.056523083 |
| homeostatic | 9dpa | 769.5792155 | 816.4474377 | 793.0133266 | 0.08372398 |
| homeostatic | 9dpa | 34.96548017 | 45.64431927 | 40.30489972 | 0.384268742 |
| homeostatic | 9dpa | 27.57514074 | 34.21623684 | 30.89568879 | 0.302916358 |
| homeostatic | 9dpa | 56.97501089 | 50.48852601 | 53.73176845 | -0.172425979 |
| homeostatic | 9dpa | 254.8741905 | 264.3921881 | 259.6331893 | 0.05572971 |
| homeostatic | 9dpa | 137.0320671 | 132.979386 | 135.0057266 | -0.043813363 |
| homeostatic | 9dpa | 105.2691363 | 139.5697089 | 122.4194226 | 0.407760601 |
| homeostatic | 9dpa | 482.6658199 | 499.3110955 | 490.9884577 | 0.049555139 |
| homeostatic | 9dpa | 44.82292211 | 30.35603521 | 37.58947866 | -0.565461463 |
| homeostatic | 9dpa | 816.1875808 | 844.3358252 | 830.261703 | 0.050602977 |
| homeostatic | 9dpa | 27.83898409 | 31.02294829 | 29.43096619 | 0.143686807 |
| homeostatic | 9dpa | 108.2574552 | 118.0148784 | 113.1361668 | 0.120716367 |

| | | | | | |
|---|---|---|---|---|---|
| homeostatic | 9dpa | 43.2516028 | 26.90246831 | 35.07703555 | -0.683593226 |
| homeostatic | 9dpa | 38.50210253 | 46.67516785 | 42.58863519 | 0.279746385 |
| homeostatic | 9dpa | 60.83890608 | 48.0983142 | 54.46861014 | -0.33888072 |
| homeostatic | 9dpa | 25.04601479 | 12.04831389 | 18.54716434 | -1.05591522 |
| homeostatic | 9dpa | 37.25926854 | 33.81279821 | 35.53603337 | -0.127492165 |
| homeostatic | 9dpa | 43.73024613 | 46.1014969 | 44.91587152 | 0.07413368 |
| homeostatic | 9dpa | 62.94135202 | 34.17708398 | 48.559218 | -0.881705324 |
| homeostatic | 9dpa | 109.7454607 | 52.91808455 | 81.33177264 | -1.052354349 |
| homeostatic | 9dpa | 150.1414624 | 143.1728076 | 146.657135 | -0.064621771 |
| homeostatic | 9dpa | 25.37930606 | 21.16353901 | 23.27142253 | -0.245488651 |
| homeostatic | 9dpa | 73.79906453 | 66.78783394 | 70.29344923 | -0.143099966 |
| homeostatic | 9dpa | 1353.825266 | 1332.233152 | 1343.029209 | -0.020995501 |
| homeostatic | 9dpa | 74.10001436 | 63.48515478 | 68.79258457 | -0.227917474 |
| homeostatic | 9dpa | 50.49328312 | 46.88499813 | 48.68914062 | -0.112587184 |
| homeostatic | 9dpa | 18.47982976 | 9.897258646 | 14.1885442 | -0.898873404 |
| homeostatic | 9dpa | 12.21206857 | 25.37534496 | 18.79370676 | 1.05414619 |
| homeostatic | 9dpa | 76.08966805 | 93.40240307 | 84.74603556 | 0.294336997 |
| homeostatic | 9dpa | 55.65305235 | 51.85292361 | 53.75298798 | -0.110067884 |
| homeostatic | 9dpa | 576.6330151 | 590.7610916 | 583.6970533 | 0.033218104 |
| homeostatic | 9dpa | 882.5708096 | 852.68037 | 867.6255898 | -0.047004603 |
| homeostatic | 9dpa | 72.93564225 | 69.35854306 | 71.14709265 | -0.080478896 |
| homeostatic | 9dpa | 64.04488989 | 34.84809031 | 49.4464901 | -0.87662056 |
| homeostatic | 9dpa | 26.92352885 | 28.54314333 | 27.73333609 | 0.098223348 |
| homeostatic | 9dpa | 84.50886943 | 80.18632439 | 82.34759691 | -0.085196334 |
| homeostatic | 9dpa | 77.94609851 | 119.4956701 | 98.7208843 | 0.617472184 |
| homeostatic | 9dpa | 41.29519222 | 43.53008815 | 42.41264018 | 0.083074775 |
| homeostatic | 9dpa | 54.44707735 | 51.69844861 | 53.07276298 | -0.070635137 |
| homeostatic | 9dpa | 194.2871528 | 211.538111 | 202.9126319 | 0.124771436 |
| homeostatic | 9dpa | 90.95484011 | 95.71355525 | 93.33419768 | 0.073345642 |
| homeostatic | 9dpa | 8.314599878 | 17.26951226 | 12.79205607 | 1.053331762 |
| homeostatic | 9dpa | 8.314599878 | 17.26951226 | 12.79205607 | 1.053331762 |
| homeostatic | 9dpa | 61.92646134 | 80.1549681 | 71.04071472 | 0.37303946 |
| homeostatic | 9dpa | 45.71859331 | 83.78350357 | 64.75104844 | 0.873241498 |
| homeostatic | 9dpa | 33.90425876 | 21.15709788 | 27.53067832 | -0.679252036 |
| homeostatic | 9dpa | 34.17892016 | 26.04519497 | 30.11205757 | -0.391249813 |
| homeostatic | 9dpa | 92.31924324 | 97.88071865 | 95.09998094 | 0.085682708 |
| homeostatic | 9dpa | 33.0419006 | 39.0064106 | 36.0241556 | 0.249427003 |
| homeostatic | 9dpa | 17.92835599 | 32.99818864 | 25.46327231 | 0.879240748 |
| homeostatic | 9dpa | 22.28947079 | 15.29759664 | 18.79353372 | -0.538740338 |
| homeostatic | 9dpa | 25.73146259 | 20.41923213 | 23.07534736 | -0.329593424 |
| homeostatic | 9dpa | 64.09734629 | 50.72170925 | 57.40952777 | -0.341818828 |
| homeostatic | 9dpa | 88.85855378 | 83.1926456 | 86.02559969 | -0.09084393 |
| homeostatic | 9dpa | 87.74588057 | 78.86255464 | 83.30421761 | -0.153737653 |
| homeostatic | 9dpa | 56.48276907 | 39.18541362 | 47.83409134 | -0.529367079 |
| homeostatic | 9dpa | 53.85477793 | 48.31416169 | 51.08446981 | -0.15906695 |

| | | | | | |
|---|---|---|---|---|---|
| homeostatic | 9dpa | 8.574431124 | 16.06572895 | 12.32008004 | 0.905568673 |
| homeostatic | 9dpa | 56.06790164 | 58.46276153 | 57.26533159 | 0.063982488 |
| homeostatic | 9dpa | 84.39492016 | 76.60780557 | 80.50136287 | -0.136903054 |
| homeostatic | 9dpa | 31.28664612 | 15.11945273 | 23.20304943 | -1.049288513 |
| homeostatic | 9dpa | 99.46764713 | 129.9948453 | 114.7312462 | 0.387414638 |
| homeostatic | 9dpa | 58.81825569 | 40.15904182 | 49.48864876 | -0.550549054 |
| homeostatic | 9dpa | 46.50660332 | 51.97161403 | 49.23910867 | 0.14747567 |
| homeostatic | 9dpa | 35.51240999 | 32.28963092 | 33.90102045 | -0.133914855 |
| homeostatic | 9dpa | 61.80682135 | 65.05177616 | 63.42929875 | 0.06303119 |
| homeostatic | 9dpa | 266.5534423 | 241.0403284 | 253.7968853 | -0.143747607 |
| homeostatic | 9dpa | 158.1628628 | 153.0508569 | 155.6068599 | -0.052321052 |
| homeostatic | 9dpa | 316.6651703 | 335.0504174 | 325.8577939 | 0.084874273 |
| homeostatic | 9dpa | 45.94311986 | 52.57450493 | 49.2588124 | 0.195033852 |
| homeostatic | 9dpa | 85.22464875 | 175.9250624 | 130.5748556 | 1.04563336 |
| homeostatic | 9dpa | 98.35972112 | 128.00715 | 113.1834356 | 0.380793076 |
| homeostatic | 9dpa | 527.2872753 | 561.8053796 | 544.5463275 | 0.091347129 |
| homeostatic | 9dpa | 29.15678282 | 47.02952222 | 38.09315252 | 0.688834773 |
| homeostatic | 9dpa | 69.15865754 | 37.8941778 | 53.52641767 | -0.869426303 |
| homeostatic | 9dpa | 349.0184456 | 383.7778775 | 366.3981616 | 0.135220431 |
| homeostatic | 9dpa | 8.346411154 | 17.26951226 | 12.80796171 | 1.049078455 |
| homeostatic | 9dpa | 123.6835788 | 95.17745836 | 109.4305186 | -0.376231076 |
| homeostatic | 9dpa | 656.9536178 | 605.5104166 | 631.2320172 | -0.118225787 |
| homeostatic | 9dpa | 779.4742029 | 754.6025313 | 767.0383671 | -0.04530756 |
| homeostatic | 9dpa | 63.19504138 | 48.05414749 | 55.62459443 | -0.39921788 |
| homeostatic | 9dpa | 27.10653664 | 29.77947457 | 28.4430056 | 0.128611185 |
| homeostatic | 9dpa | 101.8065471 | 111.3164643 | 106.5615057 | 0.132670749 |
| homeostatic | 9dpa | 126.7536021 | 121.5240114 | 124.1388068 | -0.069248819 |
| homeostatic | 9dpa | 347.3133336 | 334.618306 | 340.9658198 | -0.054670913 |
| homeostatic | 9dpa | 33.7748928 | 30.79514533 | 32.28501906 | -0.134779484 |
| homeostatic | 9dpa | 27.12278697 | 20.85511624 | 23.98895161 | -0.374934505 |
| homeostatic | 9dpa | 34.70548132 | 40.06196954 | 37.38372543 | 0.194744907 |
| homeostatic | 9dpa | 105.4797527 | 82.25642143 | 93.86808707 | -0.358025444 |
| homeostatic | 9dpa | 11.22048304 | 23.22546381 | 17.22297343 | 1.046942797 |
| homeostatic | 9dpa | 338.5017278 | 311.7328574 | 325.1172926 | -0.120197826 |
| homeostatic | 9dpa | 33.77806201 | 69.64302106 | 51.71054153 | 1.044203763 |
| homeostatic | 9dpa | 86.95763484 | 53.45040892 | 70.20402188 | -0.703363696 |
| homeostatic | 9dpa | 31.31033288 | 29.49666489 | 30.40349888 | -0.082464097 |
| homeostatic | 9dpa | 3266.283199 | 3178.455847 | 3222.369523 | -0.038675611 |
| homeostatic | 9dpa | 23.28889808 | 26.21638893 | 24.7526435 | 0.176145499 |
| homeostatic | 9dpa | 41.39230248 | 75.24809978 | 58.32020113 | 0.86178546 |
| homeostatic | 9dpa | 71.71318256 | 114.8578981 | 93.28554032 | 0.68004903 |
| homeostatic | 9dpa | 126.4410616 | 115.7608635 | 121.1009626 | -0.126063523 |
| homeostatic | 9dpa | 245.8406324 | 277.915874 | 261.8782532 | 0.178208019 |
| homeostatic | 9dpa | 477.5028409 | 498.495082 | 487.9989615 | 0.059332233 |
| homeostatic | 9dpa | 25.03923346 | 12.12236848 | 18.58080097 | -1.045205614 |

| | | | | | |
|---|---|---|---|---|---|
| homeostatic | 9dpa | 362.5664865 | 374.7593109 | 368.6628987 | 0.045071411 |
| homeostatic | 9dpa | 25.277637 | 15.78385344 | 20.53074522 | -0.682563607 |
| homeostatic | 9dpa | 121.296307 | 135.1253083 | 128.2108076 | 0.154022944 |
| homeostatic | 9dpa | 62.93846679 | 59.19925771 | 61.06886225 | -0.092805622 |
| homeostatic | 9dpa | 1679.120463 | 1643.90107 | 1661.510767 | -0.029070768 |
| homeostatic | 9dpa | 66.94375777 | 61.50948822 | 64.22662299 | -0.11910154 |
| homeostatic | 9dpa | 44.62671941 | 64.40166651 | 54.51419296 | 0.529988182 |
| homeostatic | 9dpa | 21.9872068 | 17.52648251 | 19.75684465 | -0.318895017 |
| homeostatic | 9dpa | 43.73514055 | 69.90383491 | 56.81948773 | 0.675964949 |
| homeostatic | 9dpa | 749.6770749 | 778.1274666 | 763.9022708 | 0.054334983 |
| homeostatic | 9dpa | 18.33396444 | 29.36493446 | 23.84944945 | 0.68071822 |
| homeostatic | 9dpa | 14.54976873 | 23.60692723 | 19.07834798 | 0.695676244 |
| homeostatic | 9dpa | 2115.479542 | 2162.147438 | 2138.81349 | 0.031188374 |
| homeostatic | 9dpa | 51.29676634 | 42.6639931 | 46.98037972 | -0.26250463 |
| homeostatic | 9dpa | 25.46989166 | 35.5462439 | 30.50806778 | 0.47566484 |
| homeostatic | 9dpa | 239.3392885 | 248.5826465 | 243.9609675 | 0.053981594 |
| homeostatic | 9dpa | 856.0579142 | 835.4987227 | 845.7783185 | -0.033804794 |
| homeostatic | 9dpa | 16.77187726 | 26.58596166 | 21.67891946 | 0.66442517 |
| homeostatic | 9dpa | 49.93550559 | 53.74884029 | 51.84217294 | 0.097508032 |
| homeostatic | 9dpa | 41.31316814 | 84.99351984 | 63.15334399 | 1.0403863 |
| homeostatic | 9dpa | 660.0387069 | 637.9562522 | 648.9974795 | -0.049484411 |
| homeostatic | 9dpa | 9792.035438 | 10114.10439 | 9953.069915 | 0.046628765 |
| homeostatic | 9dpa | 65.77878091 | 61.16850052 | 63.47364071 | -0.108428628 |
| homeostatic | 9dpa | 79.63757442 | 115.256344 | 97.44695919 | 0.533487394 |
| homeostatic | 9dpa | 43.65052344 | 47.16730593 | 45.40891468 | 0.096703911 |
| homeostatic | 9dpa | 101.6943682 | 112.4108519 | 107.0526101 | 0.14397553 |
| homeostatic | 9dpa | 43.16691745 | 61.98698755 | 52.5769525 | 0.521904317 |
| homeostatic | 9dpa | 49.10080037 | 71.28705231 | 60.19392634 | 0.539067122 |
| homeostatic | 9dpa | 171.1506028 | 180.8987284 | 176.0246656 | 0.075007671 |
| homeostatic | 9dpa | 23.05358786 | 16.32578971 | 19.68968878 | -0.50199466 |
| homeostatic | 9dpa | 143.9247411 | 125.9924609 | 134.958601 | -0.191536 |
| homeostatic | 9dpa | 75.92829377 | 82.02410846 | 78.97620112 | 0.115764714 |
| homeostatic | 9dpa | 33.78795936 | 36.69495865 | 35.24145901 | 0.121315304 |
| homeostatic | 9dpa | 47.2400685 | 67.41456604 | 57.32731727 | 0.512924324 |
| homeostatic | 9dpa | 12.20271039 | 22.48462876 | 17.34366957 | 0.881767847 |
| homeostatic | 9dpa | 38.11734731 | 26.92072817 | 32.51903774 | -0.499906895 |
| homeostatic | 9dpa | 75.12470802 | 85.8879418 | 80.50632491 | 0.194083934 |
| homeostatic | 9dpa | 12.60715468 | 23.24276291 | 17.92495879 | 0.880148418 |
| homeostatic | 9dpa | 22.05635746 | 15.24909601 | 18.65272674 | -0.528450936 |
| homeostatic | 9dpa | 713.4926903 | 684.8803374 | 699.1865138 | -0.057590744 |
| homeostatic | 9dpa | 65.56467356 | 61.67558754 | 63.62013055 | -0.08580996 |
| homeostatic | 9dpa | 118.9480315 | 133.3516629 | 126.1498472 | 0.165772531 |
| homeostatic | 9dpa | 38.08428859 | 33.15312646 | 35.61870753 | -0.200381669 |
| homeostatic | 9dpa | 23.57341779 | 48.3954183 | 35.98441805 | 1.038464978 |
| homeostatic | 9dpa | 515.6365297 | 548.6694269 | 532.1529783 | 0.090125146 |

| | | | | | |
|---|---|---|---|---|---|
| homeostatic | 9dpa | 596.4619352 | 579.8967393 | 588.1793372 | -0.044094189 |
| homeostatic | 9dpa | 65.35312033 | 60.65049757 | 63.00180895 | -0.105772639 |
| homeostatic | 9dpa | 13.01453824 | 23.73662399 | 18.37558111 | 0.86861468 |
| homeostatic | 9dpa | 52.09761458 | 36.96932871 | 44.53347165 | -0.493622597 |
| homeostatic | 9dpa | 23.30400511 | 11.33958955 | 17.32179733 | -1.039170027 |
| homeostatic | 9dpa | 32.85843931 | 29.90617956 | 31.38230944 | -0.137604495 |
| homeostatic | 9dpa | 152.2190521 | 206.1758012 | 179.1974266 | 0.437081662 |
| homeostatic | 9dpa | 28.05648526 | 25.45226276 | 26.75437401 | -0.148927927 |
| homeostatic | 9dpa | 47.54151039 | 44.47620016 | 46.00885528 | -0.112148721 |
| homeostatic | 9dpa | 13.58938202 | 27.88490563 | 20.73714383 | 1.037987346 |
| homeostatic | 9dpa | 415.1799395 | 374.5568863 | 394.8684129 | -0.149584438 |
| homeostatic | 9dpa | 164.9159561 | 256.7958129 | 210.8558845 | 0.639141337 |
| homeostatic | 9dpa | 19.34491883 | 10.35192868 | 14.84842375 | -0.896418467 |
| homeostatic | 9dpa | 24.83553511 | 30.09363689 | 27.464586 | 0.267848875 |
| homeostatic | 9dpa | 140.6505204 | 131.1659195 | 135.90822 | -0.105470676 |
| homeostatic | 9dpa | 37.80819453 | 35.07082807 | 36.4395113 | -0.111432348 |
| homeostatic | 9dpa | 52.6710725 | 36.19211287 | 44.43159268 | -0.540134057 |
| homeostatic | 9dpa | 36.24124956 | 22.85575311 | 29.54850134 | -0.664405575 |
| homeostatic | 9dpa | 42.40668355 | 33.59346912 | 38.00007633 | -0.335190625 |
| homeostatic | 9dpa | 23.6204971 | 43.31747166 | 33.46898438 | 0.874239272 |
| homeostatic | 9dpa | 2634.986641 | 2709.685941 | 2672.336291 | 0.040443408 |
| homeostatic | 9dpa | 8679.980592 | 8539.49978 | 8609.740186 | -0.023588024 |
| homeostatic | 9dpa | 139.3231915 | 177.9902815 | 158.6567365 | 0.352963694 |
| homeostatic | 9dpa | 78.47241071 | 82.94216657 | 80.70728864 | 0.071334692 |
| homeostatic | 9dpa | 34.62693585 | 44.69667107 | 39.66180346 | 0.366884229 |
| homeostatic | 9dpa | 197.410155 | 127.7693824 | 162.5897687 | -0.627852359 |
| homeostatic | 9dpa | 495.8600868 | 483.338114 | 489.5991004 | -0.031862768 |
| homeostatic | 9dpa | 79.74837801 | 43.8100987 | 61.77923836 | -0.864735706 |
| homeostatic | 9dpa | 24.59260921 | 15.43532223 | 20.01396572 | -0.670680122 |
| homeostatic | 9dpa | 31.98754106 | 51.93309715 | 41.96031911 | 0.699156794 |
| homeostatic | 9dpa | 395.8606513 | 357.0782333 | 376.4694423 | -0.14889306 |
| homeostatic | 9dpa | 22.28290933 | 10.86710665 | 16.57500799 | -1.035528527 |
| homeostatic | 9dpa | 43.78788877 | 24.2394364 | 34.01366258 | -0.853728453 |
| homeostatic | 9dpa | 27.10117395 | 13.22952114 | 20.16534754 | -1.034555543 |
| homeostatic | 9dpa | 1001.359127 | 1048.232617 | 1024.795872 | 0.067510666 |
| homeostatic | 9dpa | 195.4512642 | 208.3592983 | 201.9052813 | 0.092330353 |
| homeostatic | 9dpa | 415.3396523 | 424.5111695 | 419.9254109 | 0.025521539 |
| homeostatic | 9dpa | 82.55537827 | 88.9779824 | 85.76668034 | 0.11040414 |
| homeostatic | 9dpa | 17.50622723 | 8.515296168 | 13.0107617 | -1.035344683 |
| homeostatic | 9dpa | 60.87169458 | 48.12826433 | 54.49997946 | -0.337753593 |
| homeostatic | 9dpa | 48.9022852 | 27.17672971 | 38.03950746 | -0.846652083 |
| homeostatic | 9dpa | 89.24639056 | 84.77369185 | 87.0100412 | -0.076666377 |
| homeostatic | 9dpa | 23.89511646 | 11.67521479 | 17.78516563 | -1.033716874 |
| homeostatic | 9dpa | 77.00416486 | 70.69351207 | 73.84883846 | -0.116116752 |
| homeostatic | 9dpa | 41.12758799 | 31.24233793 | 36.18496296 | -0.40021202 |

| | | | | | |
|---|---|---|---|---|---|
| homeostatic | 9dpa | 58.62978547 | 119.8121642 | 89.22097483 | 1.030843527 |
| homeostatic | 9dpa | 86.34381857 | 77.28081171 | 81.81231514 | -0.162397851 |
| homeostatic | 9dpa | 45.5357061 | 39.9182754 | 42.72699075 | -0.189340729 |
| homeostatic | 9dpa | 50.76552833 | 45.56763827 | 48.1665833 | -0.151239385 |
| homeostatic | 9dpa | 22.06075918 | 25.73814712 | 23.89945315 | 0.203490252 |
| homeostatic | 9dpa | 52.37303674 | 25.63471073 | 39.00387373 | -1.030899832 |
| homeostatic | 9dpa | 362.2828564 | 389.0768663 | 375.6798614 | 0.100707124 |
| homeostatic | 9dpa | 42.93662936 | 38.251959 | 40.59429418 | -0.167992876 |
| homeostatic | 9dpa | 48.17221268 | 61.93157896 | 55.05189582 | 0.363055327 |
| homeostatic | 9dpa | 26.60890263 | 54.38033246 | 40.49461755 | 1.030590605 |
| homeostatic | 9dpa | 108.7952769 | 94.61627714 | 101.705777 | -0.202649226 |
| homeostatic | 9dpa | 54.47541703 | 49.87238222 | 52.17389962 | -0.120503599 |
| homeostatic | 9dpa | 426.159413 | 404.7025598 | 415.4309864 | -0.075232753 |
| homeostatic | 9dpa | 68.61554613 | 89.36288932 | 78.98921773 | 0.380935515 |
| homeostatic | 9dpa | 1274.990109 | 1063.353563 | 1169.171836 | -0.262011366 |
| homeostatic | 9dpa | 187.0695851 | 172.8654733 | 179.9675292 | -0.117803895 |
| homeostatic | 9dpa | 304.7267604 | 297.7443863 | 301.2355733 | -0.035833623 |
| homeostatic | 9dpa | 54.34491712 | 38.04040212 | 46.19265962 | -0.515160798 |
| homeostatic | 9dpa | 23060.67686 | 24193.35588 | 23627.01637 | 0.069200522 |
| homeostatic | 9dpa | 58.38635286 | 68.29792751 | 63.34214018 | 0.227579642 |
| homeostatic | 9dpa | 31.06710673 | 33.33254463 | 32.19982568 | 0.096743093 |
| homeostatic | 9dpa | 36.94673289 | 25.6903273 | 31.31853009 | -0.526486584 |
| homeostatic | 9dpa | 191.505369 | 175.658315 | 183.581842 | -0.122721008 |
| homeostatic | 9dpa | 62.88708184 | 44.32695646 | 53.60701915 | -0.506466235 |
| homeostatic | 9dpa | 452.9163093 | 409.884854 | 431.4005816 | -0.144941282 |
| homeostatic | 9dpa | 124.0184292 | 191.6336638 | 157.8260465 | 0.627604343 |
| homeostatic | 9dpa | 123.3676848 | 129.5037536 | 126.4357192 | 0.070899986 |
| homeostatic | 9dpa | 273.2662826 | 292.0388429 | 282.6525628 | 0.094282573 |
| homeostatic | 9dpa | 142.3191927 | 132.012341 | 137.1657668 | -0.104084459 |
| homeostatic | 9dpa | 58.37879693 | 54.25158662 | 56.31519177 | -0.100814909 |
| homeostatic | 9dpa | 23.51004869 | 37.85820482 | 30.68412675 | 0.685933649 |
| homeostatic | 9dpa | 225.1552248 | 200.3138187 | 212.7345217 | -0.167547273 |
| homeostatic | 9dpa | 41.85270235 | 32.74808263 | 37.30039249 | -0.354104896 |
| homeostatic | 9dpa | 53.33502637 | 29.64813223 | 41.4915793 | -0.846512242 |
| homeostatic | 9dpa | 21.00634535 | 24.39198577 | 22.69916556 | 0.210111197 |
| homeostatic | 9dpa | 245.0481729 | 383.4070212 | 314.2275971 | 0.645682151 |
| homeostatic | 9dpa | 455.3719249 | 435.7656353 | 445.5687801 | -0.06272407 |
| homeostatic | 9dpa | 62.46628218 | 65.23276376 | 63.84952297 | 0.077628601 |
| homeostatic | 9dpa | 38.96651938 | 55.98047734 | 47.47349836 | 0.520986558 |
| homeostatic | 9dpa | 738.968825 | 719.9211792 | 729.4450021 | -0.036503175 |
| homeostatic | 9dpa | 11.69240608 | 23.82122593 | 17.75681601 | 1.027654009 |
| homeostatic | 9dpa | 17.07352339 | 8.375697564 | 12.72461048 | -1.028602707 |
| homeostatic | 9dpa | 57.23371349 | 52.91797034 | 55.07584191 | -0.123094053 |
| homeostatic | 9dpa | 67.72199022 | 53.31393869 | 60.51796446 | -0.341720115 |
| homeostatic | 9dpa | 143.4773031 | 149.8286621 | 146.6529826 | 0.05140063 |

| | | | | | |
|---|---|---|---|---|---|
| homeostatic | 9dpa | 36.99825212 | 20.62472308 | 28.8114876 | -0.842551462 |
| homeostatic | 9dpa | 104.7756858 | 138.4055963 | 121.590641 | 0.401214851 |
| homeostatic | 9dpa | 74.44921761 | 81.34629994 | 77.89775878 | 0.128240526 |
| homeostatic | 9dpa | 40.67332028 | 52.47743464 | 46.57537746 | 0.366139299 |
| homeostatic | 9dpa | 28.09075387 | 34.3141767 | 31.20246528 | 0.288184957 |
| homeostatic | 9dpa | 71.56745768 | 65.7546355 | 68.66104659 | -0.121073839 |
| homeostatic | 9dpa | 462.5594041 | 479.0958955 | 470.8276498 | 0.053031713 |
| homeostatic | 9dpa | 32.07608355 | 29.60600148 | 30.84104251 | -0.130790166 |
| homeostatic | 9dpa | 458.2734941 | 392.4608751 | 425.3671846 | -0.224774481 |
| homeostatic | 9dpa | 513.9532262 | 531.9444685 | 522.9488474 | 0.048466072 |
| homeostatic | 9dpa | 48.05493605 | 51.2744201 | 49.66467808 | 0.09632489 |
| homeostatic | 9dpa | 27.88933318 | 13.70200404 | 20.79566861 | -1.025493865 |
| homeostatic | 9dpa | 402.3677891 | 411.2925929 | 406.830191 | 0.034075471 |
| homeostatic | 9dpa | 55.91256185 | 53.23603736 | 54.57429961 | -0.067358849 |
| homeostatic | 9dpa | 401.1646074 | 413.7152681 | 407.4399377 | 0.043401617 |
| homeostatic | 9dpa | 84.42915361 | 148.3938455 | 116.4114996 | 0.813528802 |
| homeostatic | 9dpa | 53.50575265 | 45.62854606 | 49.56714936 | -0.228438643 |
| homeostatic | 9dpa | 312.4620081 | 342.9739558 | 327.7179819 | 0.133007875 |
| homeostatic | 9dpa | 312.4620081 | 342.9739558 | 327.7179819 | 0.133007875 |
| homeostatic | 9dpa | 312.4620081 | 342.9739558 | 327.7179819 | 0.133007875 |
| homeostatic | 9dpa | 312.4620081 | 342.9739558 | 327.7179819 | 0.133007875 |
| homeostatic | 9dpa | 312.4620081 | 342.9739558 | 327.7179819 | 0.133007875 |
| homeostatic | 9dpa | 25.44339145 | 28.74513757 | 27.09426451 | 0.15657109 |
| homeostatic | 9dpa | 906.3171692 | 883.9291543 | 895.1231618 | -0.035863075 |
| homeostatic | 9dpa | 57.54387805 | 49.33971353 | 53.44179579 | -0.225799106 |
| homeostatic | 9dpa | 1216.416833 | 1235.499811 | 1225.958322 | 0.024446699 |
| homeostatic | 9dpa | 165.4245249 | 156.513791 | 160.969158 | -0.083469651 |
| homeostatic | 9dpa | 49.60633669 | 27.54130348 | 38.57382008 | -0.849899169 |
| homeostatic | 9dpa | 7512.176476 | 7098.650438 | 7305.413457 | -0.081559988 |
| homeostatic | 9dpa | 36.89265256 | 26.1571609 | 31.52490673 | -0.495564982 |
| homeostatic | 9dpa | 30.90170181 | 33.60964406 | 32.25567293 | 0.11985188 |
| homeostatic | 9dpa | 64.45453158 | 93.04501313 | 78.74977235 | 0.528341754 |
| homeostatic | 9dpa | 31.85659972 | 34.18691109 | 33.02175541 | 0.112034306 |
| homeostatic | 9dpa | 83.86306283 | 89.55331721 | 86.70819002 | 0.085461806 |
| homeostatic | 9dpa | 237.373447 | 227.4119727 | 232.3927098 | -0.06463682 |
| homeostatic | 9dpa | 46.73990246 | 84.46487836 | 65.60239041 | 0.853818657 |
| homeostatic | 9dpa | 47.2566149 | 33.54429926 | 40.40045708 | -0.492916909 |
| homeostatic | 9dpa | 31.38978288 | 44.33523862 | 37.86251075 | 0.500726088 |
| homeostatic | 9dpa | 980.8208635 | 969.4902259 | 975.1555447 | -0.019825607 |
| homeostatic | 9dpa | 38.49453088 | 35.90254634 | 37.19853861 | -0.114478555 |
| homeostatic | 9dpa | 5496.692706 | 5777.027116 | 5636.859911 | 0.071870639 |
| homeostatic | 9dpa | 383.0380936 | 399.2348137 | 391.1364537 | 0.061105227 |
| homeostatic | 9dpa | 170.3782975 | 176.2222455 | 173.3002715 | 0.049609552 |
| homeostatic | 9dpa | 18.56505896 | 9.137124615 | 13.85109179 | -1.024166068 |
| homeostatic | 9dpa | 142.2096141 | 70.103055 | 106.1563345 | -1.020477921 |

| | | | | | |
|---|---|---|---|---|---|
| homeostatic | 9dpa | 1307.557531 | 1428.895 | 1368.226266 | 0.12771266 |
| homeostatic | 9dpa | 74.19701436 | 84.41658329 | 79.30679882 | 0.180737144 |
| homeostatic | 9dpa | 15.95107418 | 19.91446537 | 17.93276977 | 0.323031175 |
| homeostatic | 9dpa | 105.4056162 | 95.79410941 | 100.5998628 | -0.137747142 |
| homeostatic | 9dpa | 71.72692902 | 45.23549968 | 58.48121435 | -0.663511636 |
| homeostatic | 9dpa | 17.2908022 | 8.50469216 | 12.89774718 | -1.024101463 |
| homeostatic | 9dpa | 281.3537772 | 206.0551157 | 243.7044465 | -0.44869672 |
| homeostatic | 9dpa | 22.92308884 | 36.18438155 | 29.55373519 | 0.65794852 |
| homeostatic | 9dpa | 259.7258467 | 270.7570802 | 265.2414634 | 0.061500225 |
| homeostatic | 9dpa | 58.60971613 | 62.24895835 | 60.42933724 | 0.086813267 |
| homeostatic | 9dpa | 67.54293354 | 85.51100664 | 76.52697009 | 0.338312852 |
| homeostatic | 9dpa | 73.52595766 | 51.57598665 | 62.55097215 | -0.511344791 |
| homeostatic | 9dpa | 24.33454437 | 31.23703153 | 27.78578795 | 0.361131864 |
| homeostatic | 9dpa | 10155.95102 | 10432.84577 | 10294.39839 | 0.038929785 |
| homeostatic | 9dpa | 23.03602896 | 11.33958955 | 17.18780926 | -1.022724483 |
| homeostatic | 9dpa | 23.03602896 | 11.33958955 | 17.18780926 | -1.022724483 |
| homeostatic | 9dpa | 22.98995508 | 19.98747012 | 21.4887126 | -0.214247296 |
| homeostatic | 9dpa | 596.1184951 | 605.7491671 | 600.9338311 | 0.025343838 |
| homeostatic | 9dpa | 52.78567184 | 45.06310751 | 48.92438967 | -0.223953522 |
| homeostatic | 9dpa | 35.22591375 | 39.37714144 | 37.3015276 | 0.169114878 |
| homeostatic | 9dpa | 21.39775829 | 30.41587851 | 25.9068184 | 0.508713545 |
| homeostatic | 9dpa | 129.8822579 | 200.0415759 | 164.9619169 | 0.623149716 |
| homeostatic | 9dpa | 89.76843491 | 84.17823809 | 86.9733365 | -0.096447994 |
| homeostatic | 9dpa | 51.13115435 | 56.76896665 | 53.9500605 | 0.144853592 |
| homeostatic | 9dpa | 35.66159937 | 32.99075491 | 34.32617714 | -0.12142073 |
| homeostatic | 9dpa | 1309.567648 | 1289.091662 | 1299.329655 | -0.019755806 |
| homeostatic | 9dpa | 68.00939104 | 73.88023017 | 70.94481061 | 0.112648321 |
| homeostatic | 9dpa | 46.6660268 | 42.56767023 | 44.61684851 | -0.133381818 |
| homeostatic | 9dpa | 58.99473769 | 52.75291479 | 55.87382624 | -0.164865597 |
| homeostatic | 9dpa | 54.11999513 | 51.84859734 | 52.98429624 | -0.065722609 |
| homeostatic | 9dpa | 26.69770358 | 30.852853 | 28.77527829 | 0.207649593 |
| homeostatic | 9dpa | 16.9576072 | 30.34909495 | 23.65335107 | 0.840936512 |
| homeostatic | 9dpa | 207.2786944 | 202.1174927 | 204.6980936 | -0.042343475 |
| homeostatic | 9dpa | 207.2786944 | 202.1174927 | 204.6980936 | -0.042343475 |
| homeostatic | 9dpa | 207.2786944 | 202.1174927 | 204.6980936 | -0.042343475 |
| homeostatic | 9dpa | 207.2786944 | 202.1174927 | 204.6980936 | -0.042343475 |
| homeostatic | 9dpa | 1611.046209 | 1646.617133 | 1628.831671 | 0.030317584 |
| homeostatic | 9dpa | 203.7621888 | 213.3277083 | 208.5449486 | 0.060507535 |
| homeostatic | 9dpa | 31.99480262 | 50.39587307 | 41.19533785 | 0.655056 |
| homeostatic | 9dpa | 282.2252025 | 299.4787647 | 290.8519836 | 0.087569964 |
| homeostatic | 9dpa | 25.27692529 | 40.05162481 | 32.66427505 | 0.662427825 |
| homeostatic | 9dpa | 544.6044001 | 560.8956096 | 552.7500049 | 0.046084203 |
| homeostatic | 9dpa | 48.01086719 | 68.28975855 | 58.15031287 | 0.508299367 |
| homeostatic | 9dpa | 258.0792359 | 251.2054363 | 254.6423361 | -0.044024269 |
| homeostatic | 9dpa | 34.9441252 | 17.240254 | 26.0921896 | -1.017936727 |

| | | | | | |
|---|---|---|---|---|---|
| homeostatic | 9dpa | 145.7608052 | 101.3414753 | 123.5511403 | -0.525429828 |
| homeostatic | 9dpa | 169.7293279 | 181.5273996 | 175.6283638 | 0.093183886 |
| homeostatic | 9dpa | 49.08773968 | 55.53190029 | 52.30981999 | 0.169976542 |
| homeostatic | 9dpa | 1810.574028 | 1733.959023 | 1772.266526 | -0.061883797 |
| homeostatic | 9dpa | 32.05028657 | 45.93360687 | 38.99194672 | 0.517900968 |
| homeostatic | 9dpa | 58.33301151 | 46.29544702 | 52.31422926 | -0.331886332 |
| homeostatic | 9dpa | 24.60872585 | 13.56698899 | 19.08785742 | -0.857644701 |
| homeostatic | 9dpa | 24.60872585 | 13.56698899 | 19.08785742 | -0.857644701 |
| homeostatic | 9dpa | 157.4576087 | 163.4113788 | 160.4344938 | 0.056279559 |
| homeostatic | 9dpa | 184.6117431 | 173.0665567 | 178.8391499 | -0.088176114 |
| homeostatic | 9dpa | 28.76434869 | 14.21330496 | 21.48882682 | -1.017685462 |
| homeostatic | 9dpa | 353.3035248 | 369.2766396 | 361.2900822 | 0.06390173 |
| homeostatic | 9dpa | 401.2491101 | 417.5748917 | 409.4120009 | 0.058016421 |
| homeostatic | 9dpa | 116.4417698 | 108.8278449 | 112.6348073 | -0.087974504 |
| homeostatic | 9dpa | 31.19212508 | 43.52842704 | 37.36027606 | 0.48063474 |
| homeostatic | 9dpa | 92.35386025 | 102.094631 | 97.22424565 | 0.137944392 |
| homeostatic | 9dpa | 40.02208794 | 41.70405924 | 40.86307359 | 0.069046265 |
| homeostatic | 9dpa | 85.35480258 | 95.62599736 | 90.49039997 | 0.167252689 |
| homeostatic | 9dpa | 37.19797494 | 58.31158666 | 47.7547808 | 0.649870156 |
| homeostatic | 9dpa | 30.1497874 | 16.79743305 | 23.47361023 | -0.842435189 |
| homeostatic | 9dpa | 535.217014 | 559.5318383 | 547.3744261 | 0.064887952 |
| homeostatic | 9dpa | 32.72545058 | 16.18583295 | 24.45564176 | -1.016785824 |
| homeostatic | 9dpa | 27.73262161 | 22.30847214 | 25.02054688 | -0.320774535 |
| homeostatic | 9dpa | 57.41973037 | 51.97054308 | 54.69513672 | -0.142957146 |
| homeostatic | 9dpa | 66.89622873 | 72.08539081 | 69.49080977 | 0.105774663 |
| homeostatic | 9dpa | 90.17781177 | 73.72874555 | 81.95327866 | -0.2904932 |
| homeostatic | 9dpa | 72.22812681 | 78.49554858 | 75.3618377 | 0.122133413 |
| homeostatic | 9dpa | 8.597364135 | 17.39124482 | 12.99430448 | 1.018346102 |
| homeostatic | 9dpa | 21.06024523 | 25.20984966 | 23.13504744 | 0.263863257 |
| homeostatic | 9dpa | 38.21938136 | 21.01907635 | 29.61922886 | -0.86471872 |
| homeostatic | 9dpa | 39.33653312 | 41.76414802 | 40.55034057 | 0.091304767 |
| homeostatic | 9dpa | 38.5603589 | 68.73034134 | 53.64535012 | 0.833108773 |
| homeostatic | 9dpa | 40.69583706 | 20.16948173 | 30.4326594 | -1.014682976 |
| homeostatic | 9dpa | 54.14639378 | 38.24111474 | 46.19375426 | -0.50007858 |
| homeostatic | 9dpa | 75.07350226 | 81.06762996 | 78.07056611 | 0.114577293 |
| homeostatic | 9dpa | 125.4420974 | 119.0928852 | 122.2674913 | -0.078225308 |
| homeostatic | 9dpa | 727.1326649 | 679.1618431 | 703.147254 | -0.098727428 |
| homeostatic | 9dpa | 55.58998316 | 35.1145133 | 45.35224823 | -0.66258639 |
| homeostatic | 9dpa | 1595.31939 | 1618.807881 | 1607.063635 | 0.023332279 |
| homeostatic | 9dpa | 42.0903329 | 29.80118113 | 35.94575702 | -0.501285076 |
| homeostatic | 9dpa | 48.05239311 | 85.48901101 | 66.77070206 | 0.831067583 |
| homeostatic | 9dpa | 22.42487659 | 25.20856382 | 23.81672021 | 0.144884236 |
| homeostatic | 9dpa | 125.7055645 | 122.7000212 | 124.2027929 | -0.045622904 |
| homeostatic | 9dpa | 76.18446374 | 68.69709152 | 72.44077763 | -0.142494562 |
| homeostatic | 9dpa | 19.38236685 | 27.63978452 | 23.51107569 | 0.509928672 |

| | | | | | |
|---|---|---|---|---|---|
| homeostatic | 9dpa | 43128.61144 | 44602.59014 | 43865.60079 | 0.048492197 |
| homeostatic | 9dpa | 602.642424 | 556.6860842 | 579.6642541 | -0.116018794 |
| homeostatic | 9dpa | 72.42655943 | 66.37871183 | 69.40263563 | -0.12748882 |
| homeostatic | 9dpa | 173.0371356 | 155.9026004 | 164.469868 | -0.150645547 |
| homeostatic | 9dpa | 76.83617149 | 82.87574558 | 79.85595853 | 0.102638469 |
| homeostatic | 9dpa | 47.91029539 | 56.67238406 | 52.29133973 | 0.242313167 |
| homeostatic | 9dpa | 98.22435596 | 48.73133128 | 73.47784362 | -1.01139994 |
| homeostatic | 9dpa | 1331.217607 | 1374.874006 | 1353.045807 | 0.048094616 |
| homeostatic | 9dpa | 87.89230047 | 68.63558923 | 78.26394485 | -0.356237416 |
| homeostatic | 9dpa | 37.2279193 | 32.15375032 | 34.69083481 | -0.208706222 |
| homeostatic | 9dpa | 396.6909868 | 365.6848725 | 381.1879297 | -0.117488259 |
| homeostatic | 9dpa | 17.98327512 | 25.40407219 | 21.69367365 | 0.500356837 |
| homeostatic | 9dpa | 75.26360572 | 70.51944967 | 72.8915277 | -0.100900518 |
| homeostatic | 9dpa | 83.61859522 | 65.46223434 | 74.54041478 | -0.353825554 |
| homeostatic | 9dpa | 79.5418727 | 86.70394165 | 83.12290717 | 0.122047056 |
| homeostatic | 9dpa | 4366.339996 | 4565.757665 | 4466.04883 | 0.064731127 |
| homeostatic | 9dpa | 19.699531 | 9.779142658 | 14.73933683 | -1.01369116 |
| homeostatic | 9dpa | 315.2970221 | 330.0894499 | 322.693236 | 0.065121408 |
| homeostatic | 9dpa | 1557.234766 | 1515.076727 | 1536.155746 | -0.04003564 |
| homeostatic | 9dpa | 29.37722061 | 18.35674066 | 23.86698064 | -0.679837737 |
| homeostatic | 9dpa | 639.5174973 | 607.088225 | 623.3028612 | -0.076727328 |
| homeostatic | 9dpa | 147.2826474 | 143.9666951 | 145.6246713 | -0.037714762 |
| homeostatic | 9dpa | 179.9053386 | 188.2055682 | 184.0554534 | 0.066606336 |
| homeostatic | 9dpa | 25.76473101 | 20.93627078 | 23.35050089 | -0.308894225 |
| homeostatic | 9dpa | 221.0109662 | 194.7990601 | 207.9050131 | -0.182495924 |
| homeostatic | 9dpa | 365.9424414 | 384.0597508 | 375.0010961 | 0.071389446 |
| homeostatic | 9dpa | 24.61204637 | 17.59766417 | 21.10485527 | -0.48573607 |
| homeostatic | 9dpa | 71.62617985 | 56.3361452 | 63.98116253 | -0.347883139 |
| homeostatic | 9dpa | 199.6742024 | 215.2712477 | 207.472725 | 0.110846804 |
| homeostatic | 9dpa | 65.37136197 | 102.8226315 | 84.09699675 | 0.653426072 |
| homeostatic | 9dpa | 26.82407552 | 22.65229528 | 24.7381854 | -0.247920278 |
| homeostatic | 9dpa | 59.23401723 | 86.16967076 | 72.701844 | 0.540960318 |
| homeostatic | 9dpa | 22.82478588 | 17.05296018 | 19.93887303 | -0.411497951 |
| homeostatic | 9dpa | 201.2020785 | 177.6574528 | 189.4297656 | -0.178008166 |
| homeostatic | 9dpa | 97.84445768 | 138.381764 | 118.1131109 | 0.500132907 |
| homeostatic | 9dpa | 20.74792769 | 24.15968156 | 22.45380463 | 0.218904305 |
| homeostatic | 9dpa | 50.72039929 | 45.03621677 | 47.87830803 | -0.176009577 |
| homeostatic | 9dpa | 43.79342913 | 61.87951857 | 52.83647385 | 0.500670429 |
| homeostatic | 9dpa | 52.93509895 | 58.72295043 | 55.82902469 | 0.148919296 |
| homeostatic | 9dpa | 119.9628973 | 137.1335901 | 128.5482437 | 0.196313048 |
| homeostatic | 9dpa | 33.56256722 | 21.60636785 | 27.58446753 | -0.634033355 |
| homeostatic | 9dpa | 205.1284509 | 196.5164269 | 200.8224389 | -0.061384215 |
| homeostatic | 9dpa | 29.33800713 | 40.83377796 | 35.08589254 | 0.476284929 |
| homeostatic | 9dpa | 3096.993124 | 3227.866131 | 3162.429627 | 0.059485273 |
| homeostatic | 9dpa | 47.37052171 | 45.4825298 | 46.42652575 | -0.071132856 |

| | | | | | |
|---|---|---|---|---|---|
| homeostatic | 9dpa | 210.6241391 | 196.2864135 | 203.4552763 | -0.101305925 |
| homeostatic | 9dpa | 203.1918128 | 192.7025889 | 197.9472009 | -0.071928428 |
| homeostatic | 9dpa | 75.75817069 | 69.70050523 | 72.72933796 | -0.122087049 |
| homeostatic | 9dpa | 44.93376733 | 25.22881521 | 35.08129127 | -0.833250824 |
| homeostatic | 9dpa | 25.81025203 | 40.12561675 | 32.96793439 | 0.637373937 |
| homeostatic | 9dpa | 30.97938363 | 33.7538077 | 32.36659567 | 0.125018757 |
| homeostatic | 9dpa | 97.82340819 | 127.2344931 | 112.5289506 | 0.380565762 |
| homeostatic | 9dpa | 8.834262371 | 17.81135192 | 13.32280715 | 1.010473068 |
| homeostatic | 9dpa | 21.39761799 | 33.5045606 | 27.45108929 | 0.646835923 |
| homeostatic | 9dpa | 98.93041525 | 126.9809159 | 112.9556656 | 0.359727503 |
| homeostatic | 9dpa | 76.75183719 | 85.76774407 | 81.25979063 | 0.157798879 |
| homeostatic | 9dpa | 47.01811617 | 23.39158633 | 35.20485125 | -1.007168873 |
| homeostatic | 9dpa | 294.9037532 | 274.0463772 | 284.4750652 | -0.103222667 |
| homeostatic | 9dpa | 96.2352669 | 66.48598052 | 81.36062371 | -0.535069591 |
| homeostatic | 9dpa | 2499.536163 | 2419.35735 | 2459.446757 | -0.046344438 |
| homeostatic | 9dpa | 24.64929628 | 17.7368691 | 21.19308269 | -0.476267708 |
| homeostatic | 9dpa | 53.56443091 | 46.61729937 | 50.09086514 | -0.197976646 |
| homeostatic | 9dpa | 183.027766 | 207.0988628 | 195.0633144 | 0.180060449 |
| homeostatic | 9dpa | 60.95909475 | 47.09834244 | 54.0287186 | -0.372386886 |
| homeostatic | 9dpa | 193.4186387 | 179.7223228 | 186.5704808 | -0.102907953 |
| homeostatic | 9dpa | 60.52927202 | 33.92140109 | 47.22533656 | -0.837037931 |
| homeostatic | 9dpa | 84.3359014 | 93.15459919 | 88.7452503 | 0.139915007 |
| homeostatic | 9dpa | 428.4448462 | 414.0856334 | 421.2652398 | -0.050866309 |
| homeostatic | 9dpa | 43.38790918 | 68.34143641 | 55.8646728 | 0.655822161 |
| homeostatic | 9dpa | 33.34434886 | 21.43940126 | 27.39187506 | -0.63573978 |
| homeostatic | 9dpa | 227.3468494 | 236.0930117 | 231.7199306 | 0.058232782 |
| homeostatic | 9dpa | 29.09571151 | 41.56643763 | 35.33107457 | 0.51319951 |
| homeostatic | 9dpa | 346.9643405 | 325.0647568 | 336.0145486 | -0.096865062 |
| homeostatic | 9dpa | 38.17200446 | 35.68959742 | 36.93080094 | -0.103255906 |
| homeostatic | 9dpa | 13.86671635 | 24.83526372 | 19.35099004 | 0.841934211 |
| homeostatic | 9dpa | 12.75737904 | 25.63334857 | 19.1953638 | 1.006668985 |
| homeostatic | 9dpa | 36.31032298 | 50.86750706 | 43.58891502 | 0.485948703 |
| homeostatic | 9dpa | 44.56193655 | 52.99942925 | 48.7806829 | 0.245791627 |
| homeostatic | 9dpa | 720.8639933 | 772.5217347 | 746.692864 | 0.098793085 |
| homeostatic | 9dpa | 61.72800848 | 55.68918214 | 58.70859531 | -0.13755259 |
| homeostatic | 9dpa | 86.05931554 | 54.1322518 | 70.09578367 | -0.667943219 |
| homeostatic | 9dpa | 23.23491702 | 25.63915796 | 24.43703749 | 0.1416466 |
| homeostatic | 9dpa | 20.09636685 | 12.71588149 | 16.40612417 | -0.660639765 |
| homeostatic | 9dpa | 2808.464618 | 2658.816506 | 2733.640562 | -0.078614653 |
| homeostatic | 9dpa | 27.6146766 | 17.69453689 | 22.65460675 | -0.642712965 |
| homeostatic | 9dpa | 114.9625503 | 105.5022474 | 110.2323988 | -0.124849852 |
| homeostatic | 9dpa | 114.9625503 | 105.5022474 | 110.2323988 | -0.124849852 |
| homeostatic | 9dpa | 114.9625503 | 105.5022474 | 110.2323988 | -0.124849852 |
| homeostatic | 9dpa | 114.9625503 | 105.5022474 | 110.2323988 | -0.124849852 |
| homeostatic | 9dpa | 28.60500769 | 18.03731296 | 23.32116033 | -0.665517676 |

| | | | | | |
|---|---|---|---|---|---|
| homeostatic | 9dpa | 111.1449312 | 160.5703716 | 135.8576514 | 0.530546387 |
| homeostatic | 9dpa | 46.13524093 | 35.72281356 | 40.92902724 | -0.368036531 |
| homeostatic | 9dpa | 253.7679096 | 261.7027718 | 257.7353407 | 0.047000605 |
| homeostatic | 9dpa | 221.6998996 | 205.2513267 | 213.4756131 | -0.109997343 |
| homeostatic | 9dpa | 20.57947889 | 25.29574897 | 22.93761393 | 0.299379661 |
| homeostatic | 9dpa | 53.39394269 | 67.70080275 | 60.54737272 | 0.343260444 |
| homeostatic | 9dpa | 17.18053323 | 24.1420202 | 20.66127671 | 0.493645512 |
| homeostatic | 9dpa | 112.9139444 | 78.72509872 | 95.81952155 | -0.519993311 |
| homeostatic | 9dpa | 24.0979256 | 31.21770654 | 27.65781607 | 0.372763622 |
| homeostatic | 9dpa | 22.57303188 | 35.21356908 | 28.89330048 | 0.640740343 |
| homeostatic | 9dpa | 34.5742603 | 24.41498181 | 29.49462106 | -0.503442703 |
| homeostatic | 9dpa | 392.9350722 | 408.7518416 | 400.8434569 | 0.055472593 |
| homeostatic | 9dpa | 91.33945891 | 77.90238721 | 84.62092306 | -0.229290214 |
| homeostatic | 9dpa | 17.91691972 | 22.88332184 | 20.40012078 | 0.353489411 |
| homeostatic | 9dpa | 50.53033257 | 53.23821294 | 51.88427275 | 0.066225038 |
| homeostatic | 9dpa | 289.7476566 | 300.8989018 | 295.3232792 | 0.051341441 |
| homeostatic | 9dpa | 261.6540263 | 251.4430932 | 256.5485598 | -0.049753743 |
| homeostatic | 9dpa | 10.81603875 | 19.76125472 | 15.28864674 | 0.869372205 |
| homeostatic | 9dpa | 118.5723691 | 107.8952666 | 113.2338178 | -0.130840102 |
| homeostatic | 9dpa | 23.87684433 | 30.66940039 | 27.27312236 | 0.36110869 |
| homeostatic | 9dpa | 25.91485605 | 12.94425987 | 19.42955796 | -1.002191393 |
| homeostatic | 9dpa | 55.10746395 | 52.19535625 | 53.6514101 | -0.068929578 |
| homeostatic | 9dpa | 80.45390498 | 85.9574993 | 83.20570214 | 0.097365424 |
| homeostatic | 9dpa | 333.584534 | 322.3396165 | 327.9620752 | -0.050407446 |
| homeostatic | 9dpa | 29.0718445 | 41.05998628 | 35.06591539 | 0.49919636 |
| homeostatic | 9dpa | 75.98044889 | 53.69923234 | 64.83984062 | -0.501677089 |
| homeostatic | 9dpa | 435.8769332 | 415.6822285 | 425.7795808 | -0.068853817 |
| homeostatic | 9dpa | 50.78090259 | 71.61288414 | 61.19689337 | 0.495402242 |
| homeostatic | 9dpa | 72313.52834 | 74922.57276 | 73618.05055 | 0.051158939 |
| homeostatic | 9dpa | 164.970749 | 173.7282233 | 169.3494862 | 0.068060484 |
| homeostatic | 9dpa | 144.5974776 | 158.7795723 | 151.688525 | 0.133114655 |
| homeostatic | 9dpa | 71.41775841 | 85.69534276 | 78.55655058 | 0.258406976 |
| homeostatic | 9dpa | 30.49587937 | 25.88164973 | 28.18876455 | -0.229513492 |
| homeostatic | 9dpa | 35.39947009 | 17.72469607 | 26.56208308 | -1.000407062 |
| homeostatic | 9dpa | 147.9132664 | 158.5025734 | 153.2079199 | 0.099469736 |
| homeostatic | 9dpa | 47.05192773 | 33.4288894 | 40.24040856 | -0.49302829 |
| homeostatic | 9dpa | 17.52746342 | 35.06356509 | 26.29551426 | 1.000086576 |
| homeostatic | 9dpa | 175.6023586 | 205.0075061 | 190.3049324 | 0.223475517 |
| homeostatic | 9dpa | 23.32106323 | 25.38756059 | 24.35431191 | 0.140951445 |
| homeostatic | 9dpa | 31.46766932 | 48.81314647 | 40.1404079 | 0.63221589 |
| homeostatic | 9dpa | 140.5490415 | 147.8817797 | 144.2154106 | 0.077344712 |
| homeostatic | 9dpa | 37.778466 | 21.10143311 | 29.43994956 | -0.842456375 |
| homeostatic | 9dpa | 23.35028711 | 18.07000845 | 20.71014778 | -0.368076977 |
| homeostatic | 9dpa | 29.29286424 | 27.45825826 | 28.37556125 | -0.108859508 |
| homeostatic | 9dpa | 25.09088016 | 17.45351935 | 21.27219975 | -0.526682757 |

| | | | | | |
|---|---|---|---|---|---|
| homeostatic | 9dpa | 28.3757415 | 25.08411701 | 26.72992926 | -0.172803083 |
| homeostatic | 9dpa | 57.55166494 | 82.91485618 | 70.23326056 | 0.525548688 |
| homeostatic | 9dpa | 61.91717868 | 68.63523086 | 65.27620477 | 0.148404452 |
| homeostatic | 9dpa | 1478.711093 | 1398.438178 | 1438.574635 | -0.080873396 |
| homeostatic | 9dpa | 16.46143977 | 29.06586323 | 22.7636515 | 0.81882813 |
| homeostatic | 9dpa | 100.7803103 | 89.66920737 | 95.22475883 | -0.163961251 |
| homeostatic | 9dpa | 81.5180808 | 78.85561527 | 80.18684803 | -0.058017629 |
| homeostatic | 9dpa | 56.15427415 | 59.0092716 | 57.58177288 | 0.060892567 |
| homeostatic | 9dpa | 21.697132 | 25.5047963 | 23.60096415 | 0.244824271 |
| homeostatic | 9dpa | 69.18419495 | 63.90496551 | 66.54458023 | -0.112008678 |
| homeostatic | 9dpa | 80.74200938 | 55.24957354 | 67.99579146 | -0.548262613 |
| homeostatic | 9dpa | 10.59846122 | 19.05284569 | 14.82565345 | 0.842797605 |
| homeostatic | 9dpa | 51.6885594 | 56.45739171 | 54.07297556 | 0.119728605 |
| homeostatic | 9dpa | 6631.964047 | 6842.985859 | 6737.474953 | 0.045479765 |
| homeostatic | 9dpa | 803.4120004 | 726.8041207 | 765.1080605 | -0.145227502 |
| homeostatic | 9dpa | 167.0524215 | 177.6846426 | 172.368532 | 0.091221317 |
| homeostatic | 9dpa | 41.73496377 | 74.22968164 | 57.9823227 | 0.830643633 |
| homeostatic | 9dpa | 30.38234769 | 27.56507071 | 28.9737092 | -0.136130872 |
| homeostatic | 9dpa | 34.9988239 | 32.42979338 | 33.71430864 | -0.120029346 |
| homeostatic | 9dpa | 41.0461374 | 45.67243572 | 43.35928656 | 0.145393359 |
| homeostatic | 9dpa | 810.1874328 | 835.1445573 | 822.665995 | 0.041915429 |
| homeostatic | 9dpa | 20.19885181 | 35.96770386 | 28.08327783 | 0.831240249 |
| homeostatic | 9dpa | 27.7334327 | 55.29581618 | 41.51462444 | 0.995509021 |
| homeostatic | 9dpa | 16.70452168 | 29.74698113 | 23.2257514 | 0.831144458 |
| homeostatic | 9dpa | 58.22776955 | 61.16293541 | 59.69535248 | 0.066619624 |
| homeostatic | 9dpa | 106.6574305 | 112.5283832 | 109.5929068 | 0.069273144 |
| homeostatic | 9dpa | 71.23049985 | 78.37115809 | 74.80082897 | 0.137136317 |
| homeostatic | 9dpa | 13.5112248 | 26.95277563 | 20.23200022 | 0.996123518 |
| homeostatic | 9dpa | 264.9551141 | 277.9738301 | 271.4644721 | 0.066255092 |
| homeostatic | 9dpa | 133.151051 | 153.9176836 | 143.5343673 | 0.207675969 |
| homeostatic | 9dpa | 30.56852636 | 43.57655454 | 37.07254045 | 0.510118049 |
| homeostatic | 9dpa | 839.2002999 | 805.7916724 | 822.4959862 | -0.058261255 |
| homeostatic | 9dpa | 44.9678343 | 56.9899696 | 50.97890195 | 0.344563688 |
| homeostatic | 9dpa | 10.57212079 | 21.05699573 | 15.81455826 | 0.996052587 |
| homeostatic | 9dpa | 8.346411154 | 16.63046646 | 12.4884388 | 0.996969239 |
| homeostatic | 9dpa | 43.75566498 | 21.97045475 | 32.86305986 | -0.993863769 |
| homeostatic | 9dpa | 43.75566498 | 21.97045475 | 32.86305986 | -0.993863769 |
| homeostatic | 9dpa | 272.6530108 | 255.6739374 | 264.1634741 | -0.093380248 |
| homeostatic | 9dpa | 31.61611327 | 62.91473251 | 47.26542289 | 0.993199716 |
| homeostatic | 9dpa | 182.6690866 | 189.5350845 | 186.1020856 | 0.048360539 |
| homeostatic | 9dpa | 58.67359624 | 54.48534553 | 56.57947089 | -0.112609935 |
| homeostatic | 9dpa | 38.34789604 | 41.16134144 | 39.75461874 | 0.092316537 |
| homeostatic | 9dpa | 15.92305158 | 24.95976795 | 20.44140976 | 0.648358256 |
| homeostatic | 9dpa | 248.2469986 | 257.3500295 | 252.798514 | 0.055128662 |
| homeostatic | 9dpa | 100.9177251 | 93.94512028 | 97.43142267 | -0.105396456 |

| | | | | | |
|---|---|---|---|---|---|
| homeostatic | 9dpa | 17.95245621 | 22.42656506 | 20.18951064 | 0.322296582 |
| homeostatic | 9dpa | 29.08119892 | 23.79281442 | 26.43700667 | -0.286984428 |
| homeostatic | 9dpa | 175.5464849 | 138.4691533 | 157.0078191 | -0.34175425 |
| homeostatic | 9dpa | 96.27858595 | 91.59127597 | 93.93493096 | -0.079538547 |
| homeostatic | 9dpa | 157.921195 | 166.5731211 | 162.247158 | 0.069083805 |
| homeostatic | 9dpa | 9.094093617 | 18.13186724 | 13.61298043 | 0.995319532 |
| homeostatic | 9dpa | 148.0201837 | 131.4847666 | 139.7524752 | -0.167818001 |
| homeostatic | 9dpa | 713.9629536 | 696.8003973 | 705.3816754 | -0.031464917 |
| homeostatic | 9dpa | 49.50093444 | 27.6245234 | 38.56272892 | -0.841223509 |
| homeostatic | 9dpa | 128.7640887 | 134.7758263 | 131.7699575 | 0.065138952 |
| homeostatic | 9dpa | 57.75606649 | 114.7968504 | 86.27645845 | 0.991168645 |
| homeostatic | 9dpa | 20.74273549 | 26.85629801 | 23.79951675 | 0.367578389 |
| homeostatic | 9dpa | 29.89853795 | 16.68898792 | 23.29376293 | -0.842397069 |
| homeostatic | 9dpa | 138.6552249 | 149.482062 | 144.0686434 | 0.109612752 |
| homeostatic | 9dpa | 70.25124504 | 61.18609991 | 65.71867248 | -0.19686954 |
| homeostatic | 9dpa | 30.72648568 | 53.99790009 | 42.36219288 | 0.813337665 |
| homeostatic | 9dpa | 413.2500771 | 453.4273541 | 433.3387156 | 0.132775379 |
| homeostatic | 9dpa | 12.79783044 | 22.76623156 | 17.782031 | 0.832108279 |
| homeostatic | 9dpa | 20.7055394 | 10.4061697 | 15.55585455 | -0.993063344 |
| homeostatic | 9dpa | 50.31786888 | 42.40769902 | 46.36278395 | -0.24816485 |
| homeostatic | 9dpa | 291.2452212 | 281.0847313 | 286.1649762 | -0.048420831 |
| homeostatic | 9dpa | 27.78914672 | 43.21656915 | 35.50285794 | 0.638565604 |
| homeostatic | 9dpa | 115.1094809 | 106.322396 | 110.7159385 | -0.118169151 |
| homeostatic | 9dpa | 36.36711549 | 31.48504004 | 33.92607777 | -0.204283528 |
| homeostatic | 9dpa | 44.3616979 | 22.3351935 | 33.3484457 | -0.990540236 |
| homeostatic | 9dpa | 45.00776372 | 79.47785477 | 62.24280925 | 0.819867973 |
| homeostatic | 9dpa | 34.83274295 | 44.9574434 | 39.89509317 | 0.367937083 |
| homeostatic | 9dpa | 44.87351259 | 41.45650196 | 43.16500728 | -0.119294714 |
| homeostatic | 9dpa | 130.036315 | 119.8147545 | 124.9255348 | -0.118252279 |
| homeostatic | 9dpa | 85.52498982 | 95.71479732 | 90.61989357 | 0.160441143 |
| homeostatic | 9dpa | 587.8600879 | 575.4355092 | 581.6477985 | -0.026491528 |
| homeostatic | 9dpa | 77.41991461 | 88.21704682 | 82.81848072 | 0.184958192 |
| homeostatic | 9dpa | 55.57447779 | 39.4068517 | 47.49066474 | -0.496705735 |
| homeostatic | 9dpa | 93.7987593 | 185.9303686 | 139.864564 | 0.98725282 |
| homeostatic | 9dpa | 104.3533166 | 98.68179045 | 101.5175535 | -0.075397462 |
| homeostatic | 9dpa | 58.61580485 | 52.07129124 | 55.34354804 | -0.170887778 |
| homeostatic | 9dpa | 262.4474631 | 292.1879261 | 277.3176946 | 0.15295667 |
| homeostatic | 9dpa | 262.4474631 | 292.1879261 | 277.3176946 | 0.15295667 |
| homeostatic | 9dpa | 262.4474631 | 292.1879261 | 277.3176946 | 0.15295667 |
| homeostatic | 9dpa | 65.8990005 | 58.05842933 | 61.97871492 | -0.188365603 |
| homeostatic | 9dpa | 82.5498177 | 99.12692877 | 90.83837323 | 0.264946952 |
| homeostatic | 9dpa | 138.6703783 | 146.5799692 | 142.6251737 | 0.082993091 |
| homeostatic | 9dpa | 16.68908484 | 20.66272949 | 18.67590717 | 0.303823818 |
| homeostatic | 9dpa | 11.95223732 | 21.30165221 | 16.62694477 | 0.834726276 |
| homeostatic | 9dpa | 28.30029006 | 18.18844923 | 23.24436965 | -0.639032479 |

| | | | | | |
|---|---|---|---|---|---|
| homeostatic | 9dpa | 31.06537287 | 54.95159095 | 43.00848191 | 0.822445781 |
| homeostatic | 9dpa | 121.5985597 | 61.42523982 | 91.51189976 | -0.985810084 |
| homeostatic | 9dpa | 131.2100026 | 126.6419471 | 128.9259749 | -0.058015715 |
| homeostatic | 9dpa | 7.666971945 | 15.2607052 | 11.46383857 | 0.989815831 |
| homeostatic | 9dpa | 778.8379129 | 844.1855277 | 811.5117203 | 0.115393315 |
| homeostatic | 9dpa | 378.0412677 | 347.9851365 | 363.0132021 | -0.121682073 |
| homeostatic | 9dpa | 50.45855771 | 28.75057763 | 39.60456767 | -0.811200815 |
| homeostatic | 9dpa | 1163.002123 | 1140.406072 | 1151.704097 | -0.02783079 |
| homeostatic | 9dpa | 26.24895292 | 36.62115977 | 31.43505634 | 0.47970979 |
| homeostatic | 9dpa | 156.9418738 | 179.581835 | 168.2618544 | 0.192226747 |
| homeostatic | 9dpa | 25.03171014 | 32.20085168 | 28.61628091 | 0.365447111 |
| homeostatic | 9dpa | 39.7054712 | 22.60453247 | 31.15500183 | -0.81169579 |
| homeostatic | 9dpa | 15446.13615 | 14006.47655 | 14726.30635 | -0.141200354 |
| homeostatic | 9dpa | 26.05427548 | 21.80364725 | 23.92896137 | -0.256388492 |
| homeostatic | 9dpa | 9.094093617 | 18.04759337 | 13.57084349 | 0.987693143 |
| homeostatic | 9dpa | 28.02505484 | 29.65598923 | 28.84052204 | 0.099356655 |
| homeostatic | 9dpa | 104.6707381 | 114.346566 | 109.5086521 | 0.123264921 |
| homeostatic | 9dpa | 69.48959778 | 63.98923303 | 66.7394154 | -0.116591462 |
| homeostatic | 9dpa | 150.6822476 | 132.156027 | 141.4191373 | -0.189927723 |
| homeostatic | 9dpa | 48.39723033 | 46.13871736 | 47.26797385 | -0.07402763 |
| homeostatic | 9dpa | 62.687609 | 35.67245878 | 49.18003389 | -0.813392708 |
| homeostatic | 9dpa | 216.9763303 | 211.0886368 | 214.0324836 | -0.034873282 |
| homeostatic | 9dpa | 39.98540032 | 50.22935004 | 45.10737518 | 0.32986797 |
| homeostatic | 9dpa | 47.069159 | 56.72170772 | 51.89543336 | 0.268621974 |
| homeostatic | 9dpa | 193.3760481 | 234.327486 | 213.851767 | 0.275678983 |
| homeostatic | 9dpa | 326.2068144 | 335.2426063 | 330.7247103 | 0.036123751 |
| homeostatic | 9dpa | 85.12625428 | 81.36396412 | 83.2451092 | -0.060619733 |
| homeostatic | 9dpa | 31.53252224 | 34.20865767 | 32.87058996 | 0.110410352 |
| homeostatic | 9dpa | 204.8294473 | 175.3423178 | 190.0858826 | -0.224422267 |
| homeostatic | 9dpa | 88.08681707 | 96.31373926 | 92.20027816 | 0.13154692 |
| homeostatic | 9dpa | 36.68848242 | 23.70058935 | 30.19453588 | -0.630390348 |
| homeostatic | 9dpa | 63.57178941 | 58.11200625 | 60.84189783 | -0.134804596 |
| homeostatic | 9dpa | 108.931542 | 142.5240292 | 125.7277856 | 0.388846641 |
| homeostatic | 9dpa | 37.49045938 | 34.97214304 | 36.23130121 | -0.101722957 |
| homeostatic | 9dpa | 16.50010762 | 19.83963588 | 18.16987175 | 0.256746225 |
| homeostatic | 9dpa | 22.44158042 | 39.25142721 | 30.84650382 | 0.807530713 |
| homeostatic | 9dpa | 88.52462846 | 97.20668192 | 92.86565519 | 0.131392022 |
| homeostatic | 9dpa | 31.5823204 | 49.22652042 | 40.40442041 | 0.64164934 |
| homeostatic | 9dpa | 40.86224918 | 23.24134128 | 32.05179523 | -0.81416305 |
| homeostatic | 9dpa | 24.11001059 | 29.90617956 | 27.00809507 | 0.30877355 |
| homeostatic | 9dpa | 56.7226101 | 79.62324508 | 68.17292759 | 0.490468819 |
| homeostatic | 9dpa | 59.29348134 | 69.69617242 | 64.49482688 | 0.232632378 |
| homeostatic | 9dpa | 7.794937386 | 15.45107977 | 11.62300858 | 0.986439083 |
| homeostatic | 9dpa | 67.2447922 | 43.18461266 | 55.21470243 | -0.639437323 |
| homeostatic | 9dpa | 221.0190642 | 213.7065705 | 217.3628174 | -0.04019125 |

| | | | | | |
|---|---|---|---|---|---|
| homeostatic | 9dpa | 1319.724404 | 1349.579174 | 1334.651789 | 0.032861021 |
| homeostatic | 9dpa | 153.029126 | 199.0393542 | 176.0342401 | 0.378787598 |
| homeostatic | 9dpa | 53.41084039 | 75.88582933 | 64.64833486 | 0.506335369 |
| homeostatic | 9dpa | 140.0728011 | 160.4444819 | 150.2586415 | 0.193080844 |
| homeostatic | 9dpa | 86.75129926 | 67.97469177 | 77.36299552 | -0.350061608 |
| homeostatic | 9dpa | 42.56201763 | 39.91671062 | 41.23936412 | -0.08579673 |
| homeostatic | 9dpa | 27.32403257 | 15.44204049 | 21.38303653 | -0.823120017 |
| homeostatic | 9dpa | 61.87269258 | 39.3418424 | 50.60726749 | -0.652742644 |
| homeostatic | 9dpa | 31.61697033 | 28.69288044 | 30.15492538 | -0.144588491 |
| homeostatic | 9dpa | 78.70987141 | 50.40861061 | 64.55924101 | -0.643261575 |
| homeostatic | 9dpa | 30.00750814 | 19.32959868 | 24.66855341 | -0.632778787 |
| homeostatic | 9dpa | 335.0316576 | 297.7113115 | 316.3714845 | -0.170600217 |
| homeostatic | 9dpa | 96.19350098 | 93.03260792 | 94.61305445 | -0.052678098 |
| homeostatic | 9dpa | 87.12229568 | 94.13909459 | 90.63069514 | 0.106237469 |
| homeostatic | 9dpa | 39.90805854 | 31.77918209 | 35.84362032 | -0.326582081 |
| homeostatic | 9dpa | 52.20617378 | 72.89957701 | 62.55287539 | 0.482414194 |
| homeostatic | 9dpa | 67.00338805 | 73.39671069 | 70.20004937 | 0.121710825 |
| homeostatic | 9dpa | 74.22718762 | 80.32495388 | 77.27607075 | 0.107960077 |
| homeostatic | 9dpa | 32.70075269 | 29.69717482 | 31.19896375 | -0.136737418 |
| homeostatic | 9dpa | 17.54733741 | 8.883315598 | 13.2153265 | -0.983165146 |
| homeostatic | 9dpa | 109.0839458 | 69.77789658 | 89.43092117 | -0.643488669 |
| homeostatic | 9dpa | 44.19861933 | 25.16086567 | 34.6797425 | -0.814448894 |
| homeostatic | 9dpa | 42.14277821 | 37.43937703 | 39.79107762 | -0.170355498 |
| homeostatic | 9dpa | 528.7653545 | 557.7661153 | 543.2657349 | 0.076140166 |
| homeostatic | 9dpa | 307.440477 | 331.6189684 | 319.5297227 | 0.106721431 |
| homeostatic | 9dpa | 166.4478774 | 129.5632987 | 148.005588 | -0.360988817 |
| homeostatic | 9dpa | 346.2725347 | 321.3605291 | 333.8165319 | -0.107172475 |
| homeostatic | 9dpa | 20.146863 | 17.27870441 | 18.7127837 | -0.235746243 |
| homeostatic | 9dpa | 14.29071854 | 28.19261128 | 21.24166491 | 0.980696153 |
| homeostatic | 9dpa | 14.29071854 | 28.19261128 | 21.24166491 | 0.980696153 |
| homeostatic | 9dpa | 124.196291 | 139.1465465 | 131.6714188 | 0.160195033 |
| homeostatic | 9dpa | 72.07072802 | 100.9170817 | 86.49390487 | 0.485807906 |
| homeostatic | 9dpa | 27.79662116 | 17.81349426 | 22.80505771 | -0.643145318 |
| homeostatic | 9dpa | 25.55553338 | 39.71424451 | 32.63488895 | 0.633459668 |
| homeostatic | 9dpa | 125.3282465 | 63.61427137 | 94.47125895 | -0.977642724 |
| homeostatic | 9dpa | 14.43194719 | 28.49251959 | 21.46223339 | 0.979561896 |
| homeostatic | 9dpa | 338.7492598 | 253.8382207 | 296.2937402 | -0.416131525 |
| homeostatic | 9dpa | 16.68693894 | 32.92127137 | 24.80410515 | 0.979095572 |
| homeostatic | 9dpa | 682.367653 | 708.3453288 | 695.3564909 | 0.051921446 |
| homeostatic | 9dpa | 1121.180153 | 1162.712804 | 1141.946479 | 0.053294295 |
| homeostatic | 9dpa | 49.31585362 | 56.63064611 | 52.97324986 | 0.193525899 |
| homeostatic | 9dpa | 38.68988959 | 35.66866151 | 37.17927555 | -0.100994762 |
| homeostatic | 9dpa | 17.44912959 | 30.6499666 | 24.04954809 | 0.813912521 |
| homeostatic | 9dpa | 27.70650048 | 30.16229472 | 28.9343976 | 0.127125212 |
| homeostatic | 9dpa | 28.75532772 | 37.88577779 | 33.32055275 | 0.393741542 |

| | | | | | |
|---|---|---|---|---|---|
| homeostatic | 9dpa | 55.83211109 | 71.09576783 | 63.46393946 | 0.347774502 |
| homeostatic | 9dpa | 325.5585208 | 303.9252272 | 314.741874 | -0.099581928 |
| homeostatic | 9dpa | 658.2497838 | 687.7418087 | 672.9957962 | 0.064191588 |
| homeostatic | 9dpa | 48.33595356 | 44.30586523 | 46.3209094 | -0.126620854 |
| homeostatic | 9dpa | 48.31773347 | 43.07470842 | 45.69622094 | -0.164040033 |
| homeostatic | 9dpa | 10624.48245 | 10940.07627 | 10782.27936 | 0.042208004 |
| homeostatic | 9dpa | 133.4752014 | 67.78843616 | 100.6318188 | -0.976905085 |
| homeostatic | 9dpa | 26.24295587 | 51.67283469 | 38.95789528 | 0.97770866 |
| homeostatic | 9dpa | 369.9410297 | 347.2955891 | 358.6183094 | -0.089559781 |
| homeostatic | 9dpa | 28.58143708 | 56.2795117 | 42.43047439 | 0.977407443 |
| homeostatic | 9dpa | 63.52546102 | 69.17495423 | 66.35020763 | 0.121468971 |
| homeostatic | 9dpa | 361.5069547 | 349.3611905 | 355.4340726 | -0.049084594 |
| homeostatic | 9dpa | 13.67616752 | 21.75018907 | 17.7131783 | 0.670285547 |
| homeostatic | 9dpa | 65.21764279 | 33.149747 | 49.1836949 | -0.976862118 |
| homeostatic | 9dpa | 141.1091979 | 129.7860291 | 135.4476135 | -0.126169938 |
| homeostatic | 9dpa | 24.26430533 | 21.61838291 | 22.94134412 | -0.149840678 |
| homeostatic | 9dpa | 220.2503084 | 197.150172 | 208.7002402 | -0.161328378 |
| homeostatic | 9dpa | 412.1745262 | 429.5111686 | 420.8428474 | 0.057076246 |
| homeostatic | 9dpa | 29.51075498 | 37.87037486 | 33.69056492 | 0.357292601 |
| homeostatic | 9dpa | 79.28834087 | 76.58606877 | 77.93720482 | -0.05465868 |
| homeostatic | 9dpa | 29.89477788 | 41.81744457 | 35.85611123 | 0.48260483 |
| homeostatic | 9dpa | 95.35604512 | 68.66316426 | 82.00960469 | -0.472835491 |
| homeostatic | 9dpa | 208.7397893 | 221.2051164 | 214.9724528 | 0.083944576 |
| homeostatic | 9dpa | 21.28625282 | 13.72589053 | 17.50607168 | -0.637370499 |
| homeostatic | 9dpa | 63.32701576 | 69.40931406 | 66.36816491 | 0.136465252 |
| homeostatic | 9dpa | 35.51607368 | 48.73108832 | 42.123581 | 0.457118796 |
| homeostatic | 9dpa | 34.4181773 | 17.51282218 | 25.96549974 | -0.975318269 |
| homeostatic | 9dpa | 1004.265207 | 978.8076071 | 991.5364068 | -0.037387564 |
| homeostatic | 9dpa | 54.48031821 | 42.21024053 | 48.34527937 | -0.369186769 |
| homeostatic | 9dpa | 78.61959862 | 100.1943467 | 89.40697264 | 0.349832587 |
| homeostatic | 9dpa | 72.45450495 | 62.84282667 | 67.64866581 | -0.204991984 |
| homeostatic | 9dpa | 5069.176012 | 4839.569546 | 4954.372779 | -0.0668405 |
| homeostatic | 9dpa | 50.9313171 | 64.22329343 | 57.57730526 | 0.336152829 |
| homeostatic | 9dpa | 163.5904561 | 125.2420798 | 144.4162679 | -0.385187654 |
| homeostatic | 9dpa | 20.90354018 | 10.6308652 | 15.76720269 | -0.975701374 |
| homeostatic | 9dpa | 54.43684913 | 63.77479152 | 59.10582032 | 0.22904853 |
| homeostatic | 9dpa | 26.21183848 | 27.93799737 | 27.07491792 | 0.106091672 |
| homeostatic | 9dpa | 291.9857476 | 276.280241 | 284.1329943 | -0.076447308 |
| homeostatic | 9dpa | 78.85624635 | 44.92293658 | 61.88959147 | -0.813074488 |
| homeostatic | 9dpa | 125.2105084 | 133.2561583 | 129.2333333 | 0.090750037 |
| homeostatic | 9dpa | 165.897841 | 161.2927052 | 163.5952731 | -0.04650334 |
| homeostatic | 9dpa | 38.32225708 | 40.85445627 | 39.58835667 | 0.096206207 |
| homeostatic | 9dpa | 239.3211205 | 233.6480432 | 236.4845818 | -0.037065516 |
| homeostatic | 9dpa | 44.59667621 | 69.34376258 | 56.97021939 | 0.635890036 |
| homeostatic | 9dpa | 83.97364042 | 53.76636637 | 68.8700034 | -0.642839248 |

| | | | | | |
|---|---|---|---|---|---|
| homeostatic | 9dpa | 680.6217923 | 602.3379394 | 641.4798658 | -0.17662802 |
| homeostatic | 9dpa | 13.4046671 | 16.43133403 | 14.91800057 | 0.292395857 |
| homeostatic | 9dpa | 97.18663282 | 124.9047372 | 111.045685 | 0.362149257 |
| homeostatic | 9dpa | 338.1491712 | 317.1913076 | 327.6702394 | -0.091724177 |
| homeostatic | 9dpa | 298.5254137 | 318.7102555 | 308.6178346 | 0.094731813 |
| homeostatic | 9dpa | 49.24465276 | 31.84905333 | 40.54685304 | -0.628374106 |
| homeostatic | 9dpa | 270.4615669 | 283.836359 | 277.148963 | 0.066861621 |
| homeostatic | 9dpa | 65.33175834 | 47.25800298 | 56.29488066 | -0.465808919 |
| homeostatic | 9dpa | 65.7363335 | 74.39298484 | 70.06465917 | 0.181342045 |
| homeostatic | 9dpa | 8.79446782 | 17.31793099 | 13.05619941 | 0.97476173 |
| homeostatic | 9dpa | 8.79446782 | 17.31793099 | 13.05619941 | 0.97476173 |
| homeostatic | 9dpa | 9.737479679 | 17.57452669 | 13.65600318 | 0.852301136 |
| homeostatic | 9dpa | 26.72451516 | 30.99202822 | 28.85827169 | 0.215810486 |
| homeostatic | 9dpa | 58.49039334 | 33.50151734 | 45.99595534 | -0.804003902 |
| homeostatic | 9dpa | 129.4672322 | 164.3945511 | 146.9308916 | 0.345266952 |
| homeostatic | 9dpa | 35.8543688 | 55.58776988 | 45.72106934 | 0.631100056 |
| homeostatic | 9dpa | 76.54389297 | 85.43316303 | 80.988528 | 0.152852238 |
| homeostatic | 9dpa | 55.88841774 | 31.90554035 | 43.89697904 | -0.807991991 |
| homeostatic | 9dpa | 210.5519165 | 107.4898592 | 159.0208879 | -0.969968055 |
| homeostatic | 9dpa | 119.2577022 | 168.1628013 | 143.7102518 | 0.495256485 |
| homeostatic | 9dpa | 76.65632315 | 71.95408683 | 74.30520499 | -0.084782702 |
| homeostatic | 9dpa | 35.12233381 | 28.28190084 | 31.70211732 | -0.314898005 |
| homeostatic | 9dpa | 495.6028325 | 519.2735748 | 507.4382036 | 0.06762696 |
| homeostatic | 9dpa | 10.29390709 | 20.18892316 | 15.24141513 | 0.97220721 |
| homeostatic | 9dpa | 44.69097435 | 22.81369802 | 33.75233618 | -0.970164889 |
| homeostatic | 9dpa | 23.23711173 | 16.74632214 | 19.99171693 | -0.469718698 |
| homeostatic | 9dpa | 132.7722047 | 199.6680461 | 166.2201254 | 0.588591518 |
| homeostatic | 9dpa | 639.9365044 | 629.9555565 | 634.9460304 | -0.024335225 |
| homeostatic | 9dpa | 234.7915492 | 219.9634623 | 227.3775057 | -0.093260818 |
| homeostatic | 9dpa | 29.07432132 | 22.97193939 | 26.02313036 | -0.338703783 |
| homeostatic | 9dpa | 75.14363321 | 63.64747836 | 69.39555578 | -0.236280817 |
| homeostatic | 9dpa | 40.94993565 | 46.87040664 | 43.91017115 | 0.197181346 |
| homeostatic | 9dpa | 71.53678802 | 57.28529959 | 64.41104381 | -0.317935138 |
| homeostatic | 9dpa | 81.213284 | 52.02260413 | 66.61794407 | -0.64102001 |
| homeostatic | 9dpa | 96.19179427 | 87.0272654 | 91.60952983 | -0.141854279 |
| homeostatic | 9dpa | 23.48979809 | 16.75737967 | 20.12358888 | -0.482405813 |
| homeostatic | 9dpa | 53.95462235 | 38.4191716 | 46.18689697 | -0.489736524 |
| homeostatic | 9dpa | 99.45104362 | 103.1305082 | 101.2907759 | 0.04936858 |
| homeostatic | 9dpa | 37.46796256 | 28.86097853 | 33.16447055 | -0.379949806 |
| homeostatic | 9dpa | 45.81327439 | 48.23223751 | 47.02275595 | 0.069596249 |
| homeostatic | 9dpa | 19.22751222 | 37.62271402 | 28.42511312 | 0.968694663 |
| homeostatic | 9dpa | 46.54615102 | 42.18328387 | 44.36471744 | -0.134201622 |
| homeostatic | 9dpa | 34.44621667 | 27.52192824 | 30.98407245 | -0.318910416 |
| homeostatic | 9dpa | 707.174463 | 794.0984299 | 750.6364465 | 0.166798746 |
| homeostatic | 9dpa | 19.18374802 | 24.84898825 | 22.01636813 | 0.368281666 |

| | | | | | |
|---|---|---|---|---|---|
| homeostatic | 9dpa | 45.34883394 | 23.1885629 | 34.26869842 | -0.968190989 |
| homeostatic | 9dpa | 45.34883394 | 23.1885629 | 34.26869842 | -0.968190989 |
| homeostatic | 9dpa | 84.22393633 | 63.75040153 | 73.98716893 | -0.399515203 |
| homeostatic | 9dpa | 16.90073874 | 8.629506581 | 12.76512266 | -0.970797435 |
| homeostatic | 9dpa | 121.3037141 | 111.8640818 | 116.5838979 | -0.116340536 |
| homeostatic | 9dpa | 114.974084 | 109.2210912 | 112.0975876 | -0.071273096 |
| homeostatic | 9dpa | 22.0237885 | 33.90729478 | 27.96554164 | 0.621931527 |
| homeostatic | 9dpa | 78.63389415 | 91.36396452 | 84.99892934 | 0.220065301 |
| homeostatic | 9dpa | 90.52081982 | 100.759115 | 95.63996742 | 0.149480442 |
| homeostatic | 9dpa | 20.53944838 | 40.16104631 | 30.35024735 | 0.967909405 |
| homeostatic | 9dpa | 367.5812275 | 356.7855438 | 362.1833856 | -0.036668313 |
| homeostatic | 9dpa | 95.03706093 | 101.6893658 | 98.36321337 | 0.094086272 |
| homeostatic | 9dpa | 114.2529048 | 58.43830704 | 86.34560591 | -0.966525678 |
| homeostatic | 9dpa | 60.96548031 | 48.94349717 | 54.95448874 | -0.317090109 |
| homeostatic | 9dpa | 33.00531907 | 30.7180623 | 31.86169069 | -0.101177898 |
| homeostatic | 9dpa | 19.85762313 | 38.83277961 | 29.34520137 | 0.967604973 |
| homeostatic | 9dpa | 93.34151664 | 86.16319766 | 89.75235715 | -0.116611879 |
| homeostatic | 9dpa | 34.30756016 | 26.29029814 | 30.29892915 | -0.388436882 |
| homeostatic | 9dpa | 30.17995396 | 33.77265176 | 31.97630286 | 0.15319437 |
| homeostatic | 9dpa | 74.19080702 | 76.91426864 | 75.55253783 | 0.0570672 |
| homeostatic | 9dpa | 70.4909246 | 75.80801043 | 73.14946751 | 0.099528087 |
| homeostatic | 9dpa | 400.8107318 | 391.5604308 | 396.1855813 | -0.032622411 |
| homeostatic | 9dpa | 34.81114345 | 53.27666563 | 44.04390454 | 0.613616656 |
| homeostatic | 9dpa | 104.2239099 | 99.28075934 | 101.7523346 | -0.067339652 |
| homeostatic | 9dpa | 511.6726327 | 563.9749363 | 537.8237845 | 0.140694225 |
| homeostatic | 9dpa | 132.5015108 | 135.6888682 | 134.0951895 | 0.046925266 |
| homeostatic | 9dpa | 3118.051258 | 3055.866226 | 3086.958742 | -0.028319854 |
| homeostatic | 9dpa | 141.5497153 | 146.0608936 | 143.8053044 | 0.041062246 |
| homeostatic | 9dpa | 85.39428906 | 121.0406237 | 103.2174564 | 0.503382394 |
| homeostatic | 9dpa | 60.29550409 | 70.11029615 | 65.20290012 | 0.217485118 |
| homeostatic | 9dpa | 51.96524484 | 40.91645115 | 46.440848 | -0.346985855 |
| homeostatic | 9dpa | 142.1401248 | 135.7619311 | 138.951028 | -0.069200465 |
| homeostatic | 9dpa | 50.06375556 | 46.11461416 | 48.08918486 | -0.125601743 |
| homeostatic | 9dpa | 33.9937747 | 23.77857881 | 28.88617676 | -0.510045649 |
| homeostatic | 9dpa | 1682.68182 | 1743.639509 | 1713.160664 | 0.051994395 |
| homeostatic | 9dpa | 224.5573709 | 230.1190728 | 227.3382218 | 0.042037644 |
| homeostatic | 9dpa | 44.19783827 | 77.40851783 | 60.80317805 | 0.80793733 |
| homeostatic | 9dpa | 42.60222564 | 39.30478756 | 40.9535066 | -0.119120843 |
| homeostatic | 9dpa | 66.71854554 | 70.55414899 | 68.63634727 | 0.085909608 |
| homeostatic | 9dpa | 41.87254672 | 48.63119541 | 45.25187107 | 0.218838882 |
| homeostatic | 9dpa | 144.727088 | 130.8996957 | 137.8133919 | -0.148045222 |
| homeostatic | 9dpa | 20.36794185 | 26.63572143 | 23.50183164 | 0.383572064 |
| homeostatic | 9dpa | 69.30006622 | 65.1931469 | 67.24660656 | -0.07473445 |
| homeostatic | 9dpa | 67.15950501 | 63.26174542 | 65.21062522 | -0.097168046 |
| homeostatic | 9dpa | 30.89884944 | 17.80595086 | 24.35240015 | -0.794280206 |

| | | | | | |
|---|---|---|---|---|---|
| homeostatic | 9dpa | 36.16774798 | 18.53329166 | 27.35051982 | -0.96250812 |
| homeostatic | 9dpa | 69.11776401 | 55.04486126 | 62.08131264 | -0.329625241 |
| homeostatic | 9dpa | 164.3162743 | 128.9273437 | 146.621809 | -0.349099453 |
| homeostatic | 9dpa | 40.31724403 | 62.454933 | 51.38608852 | 0.631624722 |
| homeostatic | 9dpa | 48.08594412 | 73.81553506 | 60.95073959 | 0.617918709 |
| homeostatic | 9dpa | 42.22165044 | 82.20591797 | 62.2137842 | 0.961003044 |
| homeostatic | 9dpa | 1635.914078 | 1586.395211 | 1611.154644 | -0.04340761 |
| homeostatic | 9dpa | 23.02667078 | 11.81207244 | 17.41937161 | -0.963023353 |
| homeostatic | 9dpa | 133.7123415 | 106.0384277 | 119.8753846 | -0.334287923 |
| homeostatic | 9dpa | 140.4336965 | 109.6480107 | 125.0408536 | -0.358552838 |
| homeostatic | 9dpa | 127.3936034 | 65.48272641 | 96.43816493 | -0.960204618 |
| homeostatic | 9dpa | 41.96469644 | 24.15739959 | 33.06104802 | -0.795375177 |
| homeostatic | 9dpa | 57.82670536 | 54.74697531 | 56.28684033 | -0.086689023 |
| homeostatic | 9dpa | 5626.887471 | 5518.553033 | 5572.720252 | -0.027561779 |
| homeostatic | 9dpa | 66.50888501 | 42.93759704 | 54.72324102 | -0.632148961 |
| homeostatic | 9dpa | 191.8099114 | 188.0999926 | 189.954952 | -0.03920187 |
| homeostatic | 9dpa | 133.236328 | 94.67486419 | 113.9555961 | -0.492012272 |
| homeostatic | 9dpa | 251.826237 | 263.1715135 | 257.4988753 | 0.061189029 |
| homeostatic | 9dpa | 130.6626187 | 123.2179673 | 126.940293 | -0.090786903 |
| homeostatic | 9dpa | 1444.801282 | 1422.414248 | 1433.607765 | -0.021978119 |
| homeostatic | 9dpa | 33.08334082 | 17.00520415 | 25.04427248 | -0.960721347 |
| homeostatic | 9dpa | 240.9748866 | 268.7133834 | 254.844135 | 0.15779841 |
| homeostatic | 9dpa | 38.46061374 | 33.69076222 | 36.07568798 | -0.18061525 |
| homeostatic | 9dpa | 22.18283055 | 17.93384861 | 20.05833958 | -0.301799975 |
| homeostatic | 9dpa | 26.46864397 | 30.69302889 | 28.58083643 | 0.217777317 |
| homeostatic | 9dpa | 55.03353172 | 76.80216915 | 65.91785044 | 0.47935355 |
| homeostatic | 9dpa | 80.72436293 | 73.82623074 | 77.27529684 | -0.125545831 |
| homeostatic | 9dpa | 88.50156594 | 96.36372459 | 92.43264527 | 0.127767714 |
| homeostatic | 9dpa | 30.80674563 | 47.91536008 | 39.36105286 | 0.636443872 |
| homeostatic | 9dpa | 127.6037866 | 122.0716461 | 124.8377163 | -0.062360695 |
| homeostatic | 9dpa | 41.52929084 | 34.72961308 | 38.12945196 | -0.264974894 |
| homeostatic | 9dpa | 482.8832424 | 469.6654682 | 476.2743553 | -0.036420132 |
| homeostatic | 9dpa | 34.99005114 | 36.62648839 | 35.80826976 | 0.068854296 |
| homeostatic | 9dpa | 38.73902691 | 25.35900692 | 32.04901692 | -0.610973645 |
| homeostatic | 9dpa | 56.50834116 | 88.29153253 | 72.39993684 | 0.643565261 |
| homeostatic | 9dpa | 35.49318536 | 38.87665077 | 37.18491807 | 0.127895524 |
| homeostatic | 9dpa | 48.63784967 | 35.00260593 | 41.8202278 | -0.472911587 |
| homeostatic | 9dpa | 1108.972012 | 1081.278127 | 1095.12507 | -0.035905026 |
| homeostatic | 9dpa | 10.2613701 | 19.93620699 | 15.09878854 | 0.960572705 |
| homeostatic | 9dpa | 36.92958797 | 64.36810655 | 50.64884726 | 0.801161668 |
| homeostatic | 9dpa | 118.2592613 | 122.8003131 | 120.5297872 | 0.056644148 |
| homeostatic | 9dpa | 332.0994224 | 320.8801311 | 326.4897767 | -0.044858577 |
| homeostatic | 9dpa | 55.30594159 | 49.36632456 | 52.33613308 | -0.160731285 |
| homeostatic | 9dpa | 66.43463598 | 58.37261148 | 62.40362373 | -0.188643926 |
| homeostatic | 9dpa | 654.5345552 | 570.4850657 | 612.5098104 | -0.198743722 |

| | | | | | |
|---|---|---|---|---|---|
| homeostatic | 9dpa | 5788.456191 | 5955.981095 | 5872.218643 | 0.041508461 |
| homeostatic | 9dpa | 109.2240574 | 98.72506429 | 103.9745608 | -0.139716222 |
| homeostatic | 9dpa | 40.23323494 | 37.64660522 | 38.93992008 | -0.089435209 |
| homeostatic | 9dpa | 84.0253584 | 79.87486907 | 81.95011373 | -0.073008 |
| homeostatic | 9dpa | 250.4422473 | 259.5780795 | 255.0101634 | 0.054858179 |
| homeostatic | 9dpa | 20.56433842 | 35.63867014 | 28.10150428 | 0.793393302 |
| homeostatic | 9dpa | 26.24295587 | 50.95236919 | 38.59766253 | 0.956985701 |
| homeostatic | 9dpa | 44.74372575 | 59.18365693 | 51.96369134 | 0.404055575 |
| homeostatic | 9dpa | 45.6640511 | 33.27595688 | 39.47000399 | -0.456139399 |
| homeostatic | 9dpa | 30.56868873 | 29.02717871 | 29.79793372 | -0.085701892 |
| homeostatic | 9dpa | 64.69599061 | 82.00683189 | 73.35141125 | 0.342424874 |
| homeostatic | 9dpa | 140.6600515 | 157.9925464 | 149.326299 | 0.167628603 |
| homeostatic | 9dpa | 56.52110895 | 54.21452091 | 55.36781493 | -0.078744729 |
| homeostatic | 9dpa | 27.99130142 | 38.05956248 | 33.02543195 | 0.444337101 |
| homeostatic | 9dpa | 46.33477158 | 37.4090491 | 41.87191034 | -0.309813982 |
| homeostatic | 9dpa | 29.0606728 | 14.97473201 | 22.0177024 | -0.957193594 |
| homeostatic | 9dpa | 41.72255044 | 46.03733591 | 43.87994318 | 0.141591252 |
| homeostatic | 9dpa | 21.19692244 | 41.16801033 | 31.18246639 | 0.955974331 |
| homeostatic | 9dpa | 488.020779 | 479.0306648 | 483.5257219 | -0.029767616 |
| homeostatic | 9dpa | 43.83158909 | 34.46433318 | 39.14796113 | -0.34152256 |
| homeostatic | 9dpa | 2737.318311 | 2816.576684 | 2776.947497 | 0.04114587 |
| homeostatic | 9dpa | 13.5112248 | 26.22648371 | 19.86885426 | 0.956710077 |
| homeostatic | 9dpa | 83.95072948 | 67.35248748 | 75.65160848 | -0.318263677 |
| homeostatic | 9dpa | 358.5886889 | 348.5549954 | 353.5718421 | -0.037524684 |
| homeostatic | 9dpa | 201.2668686 | 207.8907637 | 204.5788162 | 0.051492884 |
| homeostatic | 9dpa | 267.9901659 | 246.3909057 | 257.1905358 | -0.120092448 |
| homeostatic | 9dpa | 56.51785825 | 64.27205631 | 60.39495728 | 0.180458505 |
| homeostatic | 9dpa | 125.6776422 | 134.6121301 | 130.1448861 | 0.091730686 |
| homeostatic | 9dpa | 336.6012149 | 350.1125242 | 343.3568695 | 0.056645504 |
| homeostatic | 9dpa | 45.25587693 | 23.35042957 | 34.30315325 | -0.95494282 |
| homeostatic | 9dpa | 46.65518401 | 58.9816917 | 52.81843786 | 0.33729864 |
| homeostatic | 9dpa | 89.02387857 | 78.01201819 | 83.51794838 | -0.187946562 |
| homeostatic | 9dpa | 39.16953453 | 22.71466966 | 30.94210209 | -0.784444354 |
| homeostatic | 9dpa | 71.84066146 | 77.07795674 | 74.4593091 | 0.095315627 |
| homeostatic | 9dpa | 294.4468504 | 289.2638397 | 291.855345 | -0.030477815 |
| homeostatic | 9dpa | 31.82075139 | 34.91368142 | 33.36721641 | 0.12484814 |
| homeostatic | 9dpa | 99.92693855 | 70.28674418 | 85.10684137 | -0.50856253 |
| homeostatic | 9dpa | 21.37936576 | 32.91634342 | 27.14785459 | 0.624029312 |
| homeostatic | 9dpa | 140.0889494 | 132.4392284 | 136.2640889 | -0.081794193 |
| homeostatic | 9dpa | 52.33008797 | 48.04118496 | 50.18563647 | -0.109017159 |
| homeostatic | 9dpa | 793.8504701 | 865.9886155 | 829.9195428 | 0.125956167 |
| homeostatic | 9dpa | 79.5373232 | 74.3584345 | 76.94787885 | -0.09816881 |
| homeostatic | 9dpa | 23.60016743 | 12.18283282 | 17.89150013 | -0.954778932 |
| homeostatic | 9dpa | 148.8248781 | 136.9484909 | 142.8866845 | -0.115903085 |
| homeostatic | 9dpa | 158.6913353 | 153.8305493 | 156.2609423 | -0.044235329 |

| | | | | | |
|---|---|---|---|---|---|
| homeostatic | 9dpa | 108.0692958 | 94.2099373 | 101.1396166 | -0.198318905 |
| homeostatic | 9dpa | 149.8676274 | 156.5793974 | 153.2235124 | 0.056447124 |
| homeostatic | 9dpa | 148.0411225 | 192.0484003 | 170.0447614 | 0.374366268 |
| homeostatic | 9dpa | 254.0719667 | 333.0221776 | 293.5470722 | 0.390502441 |
| homeostatic | 9dpa | 2841.703724 | 2690.675848 | 2766.189786 | -0.079052077 |
| homeostatic | 9dpa | 19.71945797 | 11.17545981 | 15.44745889 | -0.820788778 |
| homeostatic | 9dpa | 28.63839521 | 49.26150618 | 38.94995069 | 0.78118545 |
| homeostatic | 9dpa | 526.6732938 | 544.4662826 | 535.5697882 | 0.049405748 |
| homeostatic | 9dpa | 46.94046801 | 58.41000804 | 52.67523803 | 0.31440965 |
| homeostatic | 9dpa | 182.1754554 | 321.8073345 | 251.991395 | 0.820652666 |
| homeostatic | 9dpa | 22.12455763 | 25.45069404 | 23.78762583 | 0.194611928 |
| homeostatic | 9dpa | 9.353924863 | 18.13186724 | 13.74289605 | 0.954679325 |
| homeostatic | 9dpa | 899.6304609 | 874.3524267 | 886.9914438 | -0.040712169 |
| homeostatic | 9dpa | 47.20011128 | 39.89980291 | 43.54995709 | -0.238440639 |
| homeostatic | 9dpa | 96.10709898 | 75.9676915 | 86.03739524 | -0.337989383 |
| homeostatic | 9dpa | 21.26451281 | 11.00153549 | 16.13302415 | -0.953795517 |
| homeostatic | 9dpa | 42.75436112 | 24.75345485 | 33.75390799 | -0.790855426 |
| homeostatic | 9dpa | 334.0004807 | 340.8918258 | 337.4461532 | 0.034474698 |
| homeostatic | 9dpa | 192.0717448 | 181.9028508 | 186.9872978 | -0.083416205 |
| homeostatic | 9dpa | 36.08954061 | 31.79021615 | 33.93987838 | -0.179438449 |
| homeostatic | 9dpa | 25.3690477 | 13.14072295 | 19.25488532 | -0.952474626 |
| homeostatic | 9dpa | 45.58395811 | 23.54228941 | 34.56312376 | -0.951268679 |
| homeostatic | 9dpa | 16.36272529 | 31.62963485 | 23.99618007 | 0.951986946 |
| homeostatic | 9dpa | 42.0322747 | 38.4080218 | 40.22014825 | -0.12182028 |
| homeostatic | 9dpa | 26.33190859 | 28.55834592 | 27.44512726 | 0.106880692 |
| homeostatic | 9dpa | 235.0208095 | 248.6470194 | 241.8339145 | 0.084968618 |
| homeostatic | 9dpa | 76.01333019 | 106.5892488 | 91.30128952 | 0.488287057 |
| homeostatic | 9dpa | 31.72074808 | 37.14376864 | 34.43225836 | 0.226883281 |
| homeostatic | 9dpa | 23.55569146 | 12.18283282 | 17.86926214 | -0.952250673 |
| homeostatic | 9dpa | 204.927413 | 198.0042578 | 201.4658354 | -0.052783536 |
| homeostatic | 9dpa | 17.14302923 | 22.76196413 | 19.95249668 | 0.412978453 |
| homeostatic | 9dpa | 18.69912842 | 23.20888401 | 20.95400622 | 0.312262543 |
| homeostatic | 9dpa | 80.48886298 | 73.86042378 | 77.17464338 | -0.125525963 |
| homeostatic | 9dpa | 66.21068986 | 72.94247899 | 69.57658442 | 0.139809798 |
| homeostatic | 9dpa | 15.57996749 | 30.10441178 | 22.84218963 | 0.950134812 |
| homeostatic | 9dpa | 235.2048352 | 230.8186832 | 233.0117592 | -0.029880376 |
| homeostatic | 9dpa | 26.52984768 | 40.30447602 | 33.41716185 | 0.602750983 |
| homeostatic | 9dpa | 73.73220741 | 59.21350095 | 66.47285418 | -0.315906646 |
| homeostatic | 9dpa | 10.39324985 | 20.09206911 | 15.24265948 | 0.950790995 |
| homeostatic | 9dpa | 38.27749746 | 53.79127859 | 46.03438802 | 0.489342508 |
| homeostatic | 9dpa | 932.7640475 | 972.9114959 | 952.8377717 | 0.061790105 |
| homeostatic | 9dpa | 13.0319984 | 22.82876469 | 17.93038155 | 0.808784342 |
| homeostatic | 9dpa | 94.21443474 | 89.24626383 | 91.73034929 | -0.072416603 |
| homeostatic | 9dpa | 1116.064742 | 1142.103642 | 1129.084192 | 0.03235273 |
| homeostatic | 9dpa | 116.8641439 | 120.8620033 | 118.8630736 | 0.048592167 |

| | | | | | |
|---|---|---|---|---|---|
| homeostatic | 9dpa | 448.3104276 | 462.0466927 | 455.1785602 | 0.045558197 |
| homeostatic | 9dpa | 315.9988076 | 307.2779884 | 311.638398 | -0.042194906 |
| homeostatic | 9dpa | 24.50563332 | 20.04182163 | 22.27372747 | -0.293481506 |
| homeostatic | 9dpa | 34.53060894 | 37.45310367 | 35.99185631 | 0.124930795 |
| homeostatic | 9dpa | 138.5491154 | 128.0055476 | 133.2773315 | -0.109435428 |
| homeostatic | 9dpa | 51.88242664 | 79.49905353 | 65.69074008 | 0.615291588 |
| homeostatic | 9dpa | 262.2442316 | 243.9572937 | 253.1007627 | -0.102600441 |
| homeostatic | 9dpa | 36.04334591 | 42.86427615 | 39.45381103 | 0.252096966 |
| homeostatic | 9dpa | 37.31336192 | 29.3329093 | 33.32313561 | -0.347815841 |
| homeostatic | 9dpa | 112.7297936 | 126.3807868 | 119.5552902 | 0.162717551 |
| homeostatic | 9dpa | 95.55446013 | 119.69086 | 107.6226601 | 0.325010238 |
| homeostatic | 9dpa | 23.14962918 | 25.62587477 | 24.38775197 | 0.153147335 |
| homeostatic | 9dpa | 29.29810766 | 24.5641293 | 26.93111848 | -0.248215859 |
| homeostatic | 9dpa | 120.4921682 | 131.2208154 | 125.8564918 | 0.124210392 |
| homeostatic | 9dpa | 57.93714629 | 53.35231697 | 55.64473163 | -0.1243884 |
| homeostatic | 9dpa | 11.17274359 | 21.5622205 | 16.36748204 | 0.948344014 |
| homeostatic | 9dpa | 63.10560421 | 66.96920899 | 65.0374066 | 0.079550616 |
| homeostatic | 9dpa | 31.70484197 | 18.28997536 | 24.99740866 | -0.793857885 |
| homeostatic | 9dpa | 469.5567079 | 491.8589291 | 480.7078185 | 0.067896329 |
| homeostatic | 9dpa | 27.08072807 | 23.2379431 | 25.15933559 | -0.231568845 |
| homeostatic | 9dpa | 71.55877264 | 81.42760188 | 76.49318726 | 0.188276768 |
| homeostatic | 9dpa | 79.53892483 | 63.64916755 | 71.59404619 | -0.32208024 |
| homeostatic | 9dpa | 27.35825302 | 38.25544077 | 32.80684689 | 0.480706477 |
| homeostatic | 9dpa | 122.4111942 | 133.2594611 | 127.8353276 | 0.124564002 |
| homeostatic | 9dpa | 107.0557075 | 113.2999957 | 110.1778516 | 0.077575875 |
| homeostatic | 9dpa | 41.20337342 | 29.77245288 | 35.48791315 | -0.465124934 |
| homeostatic | 9dpa | 144.3808255 | 138.1426408 | 141.2617331 | -0.050846932 |
| homeostatic | 9dpa | 112.366299 | 105.4919345 | 108.9291168 | -0.089387342 |
| homeostatic | 9dpa | 298.360692 | 287.3732742 | 292.8669831 | -0.051786945 |
| homeostatic | 9dpa | 21.85625717 | 24.88072551 | 23.36849134 | 0.185325572 |
| homeostatic | 9dpa | 459.1476307 | 490.7908385 | 474.9692346 | 0.097535952 |
| homeostatic | 9dpa | 98.90257548 | 110.7678896 | 104.8352326 | 0.15825676 |
| homeostatic | 9dpa | 69.83474313 | 75.9660337 | 72.90038842 | 0.124455944 |
| homeostatic | 9dpa | 145.5882285 | 164.4541863 | 155.0212074 | 0.176586454 |
| homeostatic | 9dpa | 171.6816175 | 176.2027417 | 173.9421796 | 0.038323957 |
| homeostatic | 9dpa | 23.88819177 | 18.41961864 | 21.1539052 | -0.3755836 |
| homeostatic | 9dpa | 84.76173942 | 67.1009979 | 75.93136866 | -0.335597343 |
| homeostatic | 9dpa | 29.5315913 | 27.38955884 | 28.46057507 | -0.104344598 |
| homeostatic | 9dpa | 171.5449801 | 220.8450631 | 196.1950216 | 0.3642644 |
| homeostatic | 9dpa | 25.12873981 | 28.89637409 | 27.01255695 | 0.190712958 |
| homeostatic | 9dpa | 88.11458852 | 149.7185345 | 118.9165615 | 0.76435769 |
| homeostatic | 9dpa | 17.85492206 | 24.4541242 | 21.15452313 | 0.452069592 |
| homeostatic | 9dpa | 17.15552003 | 25.88275011 | 21.51913507 | 0.59348981 |
| homeostatic | 9dpa | 34.32999063 | 32.24662878 | 33.2883097 | -0.083959921 |
| homeostatic | 9dpa | 210.7741178 | 204.5758808 | 207.6749993 | -0.046131368 |

| | | | | | |
|---|---|---|---|---|---|
| homeostatic | 9dpa | 39.91513014 | 28.49245705 | 34.2037936 | -0.482963891 |
| homeostatic | 9dpa | 116.2925027 | 123.2581019 | 119.7753023 | 0.08395619 |
| homeostatic | 9dpa | 35.98242527 | 37.62324338 | 36.80283432 | 0.070151392 |
| homeostatic | 9dpa | 9.152032789 | 17.62931048 | 13.39067163 | 0.945307568 |
| homeostatic | 9dpa | 70.95572802 | 60.3715563 | 65.66364216 | -0.234696774 |
| homeostatic | 9dpa | 895.8476805 | 872.7466842 | 884.2971824 | -0.035797845 |
| homeostatic | 9dpa | 1270.47524 | 1231.678495 | 1251.076868 | -0.045805615 |
| homeostatic | 9dpa | 34.1104427 | 26.89114571 | 30.50079421 | -0.345298462 |
| homeostatic | 9dpa | 36.95222905 | 19.25268711 | 28.10245808 | -0.942339691 |
| homeostatic | 9dpa | 1037.610925 | 1058.934221 | 1048.272573 | 0.030995137 |
| homeostatic | 9dpa | 1098.763984 | 1153.024511 | 1125.894248 | 0.06960648 |
| homeostatic | 9dpa | 16.28456807 | 24.98069126 | 20.63262967 | 0.616478497 |
| homeostatic | 9dpa | 140.8154832 | 133.2728473 | 137.0441653 | -0.078186985 |
| homeostatic | 9dpa | 152.6925552 | 168.087715 | 160.3901351 | 0.139490762 |
| homeostatic | 9dpa | 38.01118794 | 41.93689446 | 39.9740412 | 0.14176332 |
| homeostatic | 9dpa | 53.06458636 | 73.3814654 | 63.22302588 | 0.467034281 |
| homeostatic | 9dpa | 38.30230013 | 36.6915503 | 37.49692522 | -0.068154448 |
| homeostatic | 9dpa | 21.64792079 | 41.56895293 | 31.60843686 | 0.940987291 |
| homeostatic | 9dpa | 32.7906154 | 37.03352335 | 34.91206937 | 0.181592939 |
| homeostatic | 9dpa | 112.8200117 | 127.0274121 | 119.9237119 | 0.167857109 |
| homeostatic | 9dpa | 25.17601481 | 22.43830836 | 23.80716159 | -0.179468706 |
| homeostatic | 9dpa | 28.29512784 | 25.03419021 | 26.66465902 | -0.174202746 |
| homeostatic | 9dpa | 261.0207971 | 269.0183204 | 265.0195587 | 0.045663182 |
| homeostatic | 9dpa | 261.0207971 | 269.0183204 | 265.0195587 | 0.045663182 |
| homeostatic | 9dpa | 261.0207971 | 269.0183204 | 265.0195587 | 0.045663182 |
| homeostatic | 9dpa | 41.07341584 | 39.44301149 | 40.25821367 | -0.072041402 |
| homeostatic | 9dpa | 20.00037521 | 13.21772872 | 16.60905197 | -0.596155888 |
| homeostatic | 9dpa | 66.9135138 | 57.12759982 | 62.02055681 | -0.226676335 |
| homeostatic | 9dpa | 855.4725798 | 893.5959539 | 874.5342668 | 0.061101352 |
| homeostatic | 9dpa | 159.2654302 | 125.3098997 | 142.2876649 | -0.345468715 |
| homeostatic | 9dpa | 765.7830785 | 728.4102115 | 747.096645 | -0.070803175 |
| homeostatic | 9dpa | 49.00044293 | 52.4271744 | 50.71380866 | 0.08302568 |
| homeostatic | 9dpa | 38.45289881 | 27.53455763 | 32.99372822 | -0.483888078 |
| homeostatic | 9dpa | 3546.638094 | 3476.135832 | 3511.386963 | -0.029401924 |
| homeostatic | 9dpa | 31.74491282 | 33.75383471 | 32.74937377 | 0.076256908 |
| homeostatic | 9dpa | 15.33394389 | 29.43764919 | 22.38579654 | 0.9392702 |
| homeostatic | 9dpa | 15.33394389 | 29.43764919 | 22.38579654 | 0.9392702 |
| homeostatic | 9dpa | 844.2844668 | 803.89814 | 824.0913034 | -0.07197193 |
| homeostatic | 9dpa | 47.06002929 | 58.74092204 | 52.90047566 | 0.319700923 |
| homeostatic | 9dpa | 32.82487064 | 26.52699776 | 29.6759342 | -0.31063184 |
| homeostatic | 9dpa | 32.82487064 | 26.52699776 | 29.6759342 | -0.31063184 |
| homeostatic | 9dpa | 54.46871816 | 58.16520248 | 56.31696032 | 0.09405071 |
| homeostatic | 9dpa | 78.81539261 | 71.55692742 | 75.18616002 | -0.139203942 |
| homeostatic | 9dpa | 1097.828443 | 1051.237314 | 1074.532879 | -0.063025194 |
| homeostatic | 9dpa | 8432.813787 | 8225.004686 | 8328.909237 | -0.035793361 |

| | | | | | |
|---|---|---|---|---|---|
| homeostatic | 9dpa | 55.87128013 | 76.80147674 | 66.33637843 | 0.460002912 |
| homeostatic | 9dpa | 37.33226233 | 64.34877501 | 50.84051867 | 0.785460361 |
| homeostatic | 9dpa | 20.12404644 | 11.67471984 | 15.89938314 | -0.78382894 |
| homeostatic | 9dpa | 57.60444876 | 38.06986772 | 47.83715824 | -0.596423762 |
| homeostatic | 9dpa | 54.64640016 | 46.62403686 | 50.63521851 | -0.226253909 |
| homeostatic | 9dpa | 27.74186099 | 41.742979 | 34.74241999 | 0.588832292 |
| homeostatic | 9dpa | 126.08448 | 65.91136424 | 95.99792214 | -0.935821647 |
| homeostatic | 9dpa | 10.01569338 | 19.20062944 | 14.60816141 | 0.938861998 |
| homeostatic | 9dpa | 233.1241859 | 224.9913799 | 229.0577829 | -0.055434928 |
| homeostatic | 9dpa | 23.95231043 | 27.89664104 | 25.92447573 | 0.21981511 |
| homeostatic | 9dpa | 243.9555491 | 230.9661503 | 237.4608497 | -0.078456981 |
| homeostatic | 9dpa | 304.9718218 | 315.713221 | 310.3425214 | 0.048920902 |
| homeostatic | 9dpa | 658.2987154 | 683.4354016 | 670.8670585 | 0.052287757 |
| homeostatic | 9dpa | 120.0950886 | 78.04538763 | 99.07023811 | -0.621797159 |
| homeostatic | 9dpa | 28.84126833 | 15.06779774 | 21.95453304 | -0.935949366 |
| homeostatic | 9dpa | 20.14355319 | 27.23774688 | 23.69065003 | 0.432690305 |
| homeostatic | 9dpa | 953.3987569 | 1002.857932 | 978.1283443 | 0.073682197 |
| homeostatic | 9dpa | 152.3302907 | 147.0561729 | 149.6932318 | -0.048472725 |
| homeostatic | 9dpa | 30.28861559 | 36.0518025 | 33.17020905 | 0.244413918 |
| homeostatic | 9dpa | 713.8078088 | 695.7848035 | 704.7963062 | -0.035986108 |
| homeostatic | 9dpa | 33.10743091 | 17.31793099 | 25.21268095 | -0.935140068 |
| homeostatic | 9dpa | 81.55860944 | 103.8799001 | 92.71925479 | 0.35021095 |
| homeostatic | 9dpa | 116.4115077 | 83.81025608 | 100.1108819 | -0.473374241 |
| homeostatic | 9dpa | 357.9090532 | 345.0918828 | 351.500468 | -0.048302502 |
| homeostatic | 9dpa | 276.186896 | 283.9162364 | 280.0515662 | 0.042344287 |
| homeostatic | 9dpa | 42.25121924 | 36.58695131 | 39.41908528 | -0.212516619 |
| homeostatic | 9dpa | 65.89463222 | 47.66439026 | 56.77951124 | -0.466732169 |
| homeostatic | 9dpa | 24592.13089 | 23619.77945 | 24105.95517 | -0.058138573 |
| homeostatic | 9dpa | 202.7430278 | 188.3005746 | 195.5218012 | -0.105111055 |
| homeostatic | 9dpa | 12.50618791 | 23.87622259 | 18.19120525 | 0.934946669 |
| homeostatic | 9dpa | 75.36453569 | 71.38373398 | 73.37413483 | -0.067348281 |
| homeostatic | 9dpa | 39.13015984 | 28.77905929 | 33.95460957 | -0.441893019 |
| homeostatic | 9dpa | 294.5448166 | 286.7810831 | 290.6629498 | -0.04156146 |
| homeostatic | 9dpa | 37.76329897 | 42.14475652 | 39.95402774 | 0.157520957 |
| homeostatic | 9dpa | 26.80033948 | 15.53510622 | 21.16772285 | -0.784801374 |
| homeostatic | 9dpa | 39.53745504 | 43.54819579 | 41.54282541 | 0.145344913 |
| homeostatic | 9dpa | 44.20876323 | 25.91291794 | 35.06084059 | -0.771810419 |
| homeostatic | 9dpa | 41.99268674 | 27.37099727 | 34.681842 | -0.618432925 |
| homeostatic | 9dpa | 1707.385815 | 1791.015131 | 1749.200473 | 0.068548918 |
| homeostatic | 9dpa | 38.56055495 | 34.18788927 | 36.37422211 | -0.185440684 |
| homeostatic | 9dpa | 77.74071089 | 67.9614742 | 72.85109254 | -0.192314054 |
| homeostatic | 9dpa | 1231.22996 | 1199.418005 | 1215.323983 | -0.037317727 |
| homeostatic | 9dpa | 119.1580715 | 105.5334934 | 112.3457825 | -0.17503945 |
| homeostatic | 9dpa | 18.50116926 | 9.685899405 | 14.09353433 | -0.933645157 |
| homeostatic | 9dpa | 63.06157561 | 74.0675677 | 68.56457166 | 0.232805925 |

| | | | | | |
|---|---|---|---|---|---|
| homeostatic | 9dpa | 66.40145822 | 70.72506953 | 68.56326388 | 0.075873632 |
| homeostatic | 9dpa | 22.4834268 | 30.95875547 | 26.72109114 | 0.46243315 |
| homeostatic | 9dpa | 42760.11921 | 45351.98849 | 44056.05385 | 0.084879755 |
| homeostatic | 9dpa | 63.52860758 | 69.03167921 | 66.2801434 | 0.120313598 |
| homeostatic | 9dpa | 87.71229177 | 96.48669788 | 92.09949482 | 0.133271007 |
| homeostatic | 9dpa | 4208.640523 | 4084.858391 | 4146.749457 | -0.042607834 |
| homeostatic | 9dpa | 34.81221412 | 32.9207094 | 33.86646176 | -0.07620236 |
| homeostatic | 9dpa | 1141.046778 | 1067.66319 | 1104.354984 | -0.096791058 |
| homeostatic | 9dpa | 2694.738161 | 2745.40595 | 2720.072056 | 0.026988111 |
| homeostatic | 9dpa | 1276.573727 | 1314.815157 | 1295.694442 | 0.043179324 |
| homeostatic | 9dpa | 39.98953459 | 23.54949827 | 31.76951643 | -0.763091183 |
| homeostatic | 9dpa | 234.9671873 | 220.2101882 | 227.5886877 | -0.09364792 |
| homeostatic | 9dpa | 31334.37908 | 30559.14341 | 30946.76124 | -0.036065644 |
| homeostatic | 9dpa | 35.25809992 | 43.77795609 | 39.51802801 | 0.311115199 |
| homeostatic | 9dpa | 28.80069272 | 15.11945273 | 21.96007272 | -0.930044845 |
| homeostatic | 9dpa | 127.5823487 | 130.0287131 | 128.8055309 | 0.037501724 |
| homeostatic | 9dpa | 706.3642341 | 687.4282818 | 696.8962579 | -0.036356561 |
| homeostatic | 9dpa | 1416.40472 | 1469.984627 | 1443.194674 | 0.053488688 |
| homeostatic | 9dpa | 3110.960484 | 3147.768253 | 3129.364368 | 0.017394048 |
| homeostatic | 9dpa | 430.9742128 | 453.3283088 | 442.1512608 | 0.073687899 |
| homeostatic | 9dpa | 38.72028561 | 22.56672722 | 30.64350642 | -0.780101545 |
| homeostatic | 9dpa | 288.3320667 | 292.9559682 | 290.6440175 | 0.024701671 |
| homeostatic | 9dpa | 45.01400725 | 26.29057567 | 35.65229146 | -0.77707884 |
| homeostatic | 9dpa | 78.18514019 | 82.91344556 | 80.54929287 | 0.080318887 |
| homeostatic | 9dpa | 30.92560351 | 46.72575239 | 38.82567795 | 0.596032305 |
| homeostatic | 9dpa | 151.5843469 | 139.929759 | 145.7570529 | -0.114485287 |
| homeostatic | 9dpa | 689.625688 | 705.5810523 | 697.6033702 | 0.035046551 |
| homeostatic | 9dpa | 31.87779935 | 39.77868656 | 35.82824295 | 0.32175748 |
| homeostatic | 9dpa | 12.79783044 | 22.08057469 | 17.43920256 | 0.787039397 |
| homeostatic | 9dpa | 321.6772729 | 330.7878092 | 326.2325411 | 0.045117153 |
| homeostatic | 9dpa | 46.56109279 | 48.76115512 | 47.66112396 | 0.061822723 |
| homeostatic | 9dpa | 36.26338785 | 25.81040539 | 31.03689662 | -0.487405555 |
| homeostatic | 9dpa | 28.4452152 | 20.40786552 | 24.42654036 | -0.483050122 |
| homeostatic | 9dpa | 41.18350531 | 39.22530813 | 40.20440672 | -0.063612722 |
| homeostatic | 9dpa | 11.84250487 | 20.39858083 | 16.12054285 | 0.783876791 |
| homeostatic | 9dpa | 199.7546178 | 177.6068422 | 188.68073 | -0.169593615 |
| homeostatic | 9dpa | 36.34064902 | 40.8500225 | 38.59533576 | 0.173013436 |
| homeostatic | 9dpa | 96.55450711 | 93.10952714 | 94.83201713 | -0.05512046 |
| homeostatic | 9dpa | 37.66067748 | 56.91463396 | 47.28765572 | 0.595603295 |
| homeostatic | 9dpa | 65.87039844 | 47.8153859 | 56.84289217 | -0.46163008 |
| homeostatic | 9dpa | 24.97329216 | 37.81281729 | 31.39305473 | 0.597426837 |
| homeostatic | 9dpa | 20.36062518 | 23.79178152 | 22.07620335 | 0.224637431 |
| homeostatic | 9dpa | 91.46036756 | 94.91694652 | 93.18865704 | 0.047662784 |
| homeostatic | 9dpa | 350.980803 | 362.2323605 | 356.6065818 | 0.045504354 |
| homeostatic | 9dpa | 842.1996359 | 812.2916062 | 827.2456211 | -0.0531123 |

| | | | | | |
|---|---|---|---|---|---|
| homeostatic | 9dpa | 183.9881119 | 229.135517 | 206.5618145 | 0.316360871 |
| homeostatic | 9dpa | 63.78951013 | 68.84309126 | 66.31630069 | 0.098885024 |
| homeostatic | 9dpa | 32.29163904 | 17.00520415 | 24.64842159 | -0.925928861 |
| homeostatic | 9dpa | 70.3365808 | 77.19979426 | 73.76818753 | 0.136078835 |
| homeostatic | 9dpa | 40.28643694 | 61.31030512 | 50.79837103 | 0.604604087 |
| homeostatic | 9dpa | 45.87364327 | 57.30670456 | 51.59017392 | 0.318980979 |
| homeostatic | 9dpa | 159.505511 | 180.1829638 | 169.8442374 | 0.174563504 |
| homeostatic | 9dpa | 18.1447476 | 25.21540982 | 21.68007871 | 0.470533198 |
| homeostatic | 9dpa | 16.39702586 | 8.629506581 | 12.51326622 | -0.927150739 |
| homeostatic | 9dpa | 44.90494889 | 29.60229283 | 37.25362086 | -0.601428952 |
| homeostatic | 9dpa | 71.71886021 | 78.46971792 | 75.09428906 | 0.121850535 |
| homeostatic | 9dpa | 145.7944287 | 186.2456546 | 166.0200416 | 0.352501612 |
| homeostatic | 9dpa | 1312.937381 | 1340.606623 | 1326.772002 | 0.02965536 |
| homeostatic | 9dpa | 55.82136327 | 53.04254841 | 54.43195584 | -0.07140863 |
| homeostatic | 9dpa | 98.85028282 | 120.5869112 | 109.718597 | 0.283911993 |
| homeostatic | 9dpa | 43.00965978 | 47.17359884 | 45.09162931 | 0.14158078 |
| homeostatic | 9dpa | 93.44450149 | 81.12067528 | 87.28258839 | -0.2022259 |
| homeostatic | 9dpa | 45.73914818 | 41.34276555 | 43.54095687 | -0.139570022 |
| homeostatic | 9dpa | 132.8589228 | 122.2675142 | 127.5632185 | -0.124025024 |
| homeostatic | 9dpa | 30.83423485 | 20.36680184 | 25.60051834 | -0.598394918 |
| homeostatic | 9dpa | 377.5650384 | 361.8662869 | 369.7156627 | -0.06145048 |
| homeostatic | 9dpa | 26.01121315 | 15.18151321 | 20.59636318 | -0.777310124 |
| homeostatic | 9dpa | 92.79890059 | 89.15911474 | 90.97900767 | -0.052269899 |
| homeostatic | 9dpa | 40.71280451 | 35.30650668 | 38.00965559 | -0.205954661 |
| homeostatic | 9dpa | 28.64427375 | 18.90259198 | 23.77343287 | -0.600375246 |
| homeostatic | 9dpa | 28.64427375 | 18.90259198 | 23.77343287 | -0.600375246 |
| homeostatic | 9dpa | 94.53131966 | 89.28213356 | 91.90672661 | -0.08826013 |
| homeostatic | 9dpa | 83.21582928 | 91.23194869 | 87.22388899 | 0.128534733 |
| homeostatic | 9dpa | 65.97060519 | 43.72706765 | 54.84883642 | -0.593218171 |
| homeostatic | 9dpa | 27.78267787 | 14.66871399 | 21.22569593 | -0.923632046 |
| homeostatic | 9dpa | 34.07181988 | 27.08419374 | 30.57800681 | -0.332954879 |
| homeostatic | 9dpa | 20.25476405 | 10.69593728 | 15.47535067 | -0.924501627 |
| homeostatic | 9dpa | 41.56675585 | 27.47661854 | 34.5216872 | -0.596378571 |
| homeostatic | 9dpa | 40.24844112 | 56.38585767 | 48.31714939 | 0.484708669 |
| homeostatic | 9dpa | 18.88148644 | 25.50586669 | 22.19367656 | 0.43407557 |
| homeostatic | 9dpa | 126.3268386 | 110.4852684 | 118.4060535 | -0.192958763 |
| homeostatic | 9dpa | 49.02238493 | 43.69198741 | 46.35718617 | -0.163684765 |
| homeostatic | 9dpa | 37.65020042 | 42.80289743 | 40.22654892 | 0.186846958 |
| homeostatic | 9dpa | 411.8366239 | 389.0478892 | 400.4422565 | -0.078950819 |
| homeostatic | 9dpa | 285.292044 | 270.4955081 | 277.893776 | -0.077127012 |
| homeostatic | 9dpa | 195.744558 | 190.1108662 | 192.9277121 | -0.0479816 |
| homeostatic | 9dpa | 139.4866782 | 175.7877257 | 157.637202 | 0.333938682 |
| homeostatic | 9dpa | 384.5480876 | 364.1173391 | 374.3327134 | -0.080708412 |
| homeostatic | 9dpa | 37.78417009 | 39.41731026 | 38.60074018 | 0.068889528 |
| homeostatic | 9dpa | 37.29573473 | 46.34029556 | 41.81801514 | 0.309938868 |

| | | | | | |
| --- | --- | --- | --- | --- | --- |
| homeostatic | 9dpa | 248.9890509 | 255.8668521 | 252.4279515 | 0.039494747 |
| homeostatic | 9dpa | 131.2114802 | 126.6666551 | 128.9390676 | -0.056616521 |
| homeostatic | 9dpa | 11.33027131 | 15.66898299 | 13.49962715 | 0.468800202 |
| homeostatic | 9dpa | 33.37895315 | 22.23327598 | 27.80611457 | -0.584325686 |
| homeostatic | 9dpa | 113.3307723 | 98.95778407 | 106.1442782 | -0.193884153 |
| homeostatic | 9dpa | 58.46203039 | 110.5652236 | 84.51362702 | 0.919383536 |
| homeostatic | 9dpa | 12054.32352 | 11869.87136 | 11962.09744 | -0.022184958 |
| homeostatic | 9dpa | 295.4413772 | 281.9713918 | 288.7063845 | -0.069934624 |
| homeostatic | 9dpa | 58.56179529 | 66.49303385 | 62.52741457 | 0.177075816 |
| homeostatic | 9dpa | 164.4377267 | 145.5109741 | 154.9743504 | -0.173353718 |
| homeostatic | 9dpa | 47.57862719 | 41.82403338 | 44.70133028 | -0.18486281 |
| homeostatic | 9dpa | 19.60915839 | 14.26441886 | 16.93678862 | -0.457237351 |
| homeostatic | 9dpa | 205.6848024 | 192.426567 | 199.0556847 | -0.099292294 |
| homeostatic | 9dpa | 1438.756163 | 1395.847191 | 1417.301677 | -0.044115016 |
| homeostatic | 9dpa | 115.6127878 | 83.61055664 | 99.6116722 | -0.468180046 |
| homeostatic | 9dpa | 17.3561517 | 22.27427399 | 19.81521285 | 0.355940307 |
| homeostatic | 9dpa | 20.52274019 | 34.7397408 | 27.6312405 | 0.760280228 |
| homeostatic | 9dpa | 23.67397786 | 12.52952653 | 18.10175219 | -0.920733159 |
| homeostatic | 9dpa | 37.12753166 | 40.92893879 | 39.02823523 | 0.129680482 |
| homeostatic | 9dpa | 114.1005055 | 105.4602892 | 109.7803974 | -0.115179681 |
| homeostatic | 9dpa | 334.6044147 | 357.4770471 | 346.0407309 | 0.096614035 |
| homeostatic | 9dpa | 55.8483782 | 53.0850126 | 54.4666954 | -0.080890913 |
| homeostatic | 9dpa | 52.0481935 | 48.71115689 | 50.3796752 | -0.107507599 |
| homeostatic | 9dpa | 79.04922755 | 85.4869231 | 82.26807533 | 0.111077898 |
| homeostatic | 9dpa | 99.54859307 | 110.1028325 | 104.8257128 | 0.147873434 |
| homeostatic | 9dpa | 40.46980797 | 26.60291898 | 33.53636347 | -0.605175771 |
| homeostatic | 9dpa | 53.87120036 | 39.32170725 | 46.59645381 | -0.452642666 |
| homeostatic | 9dpa | 46.00090207 | 56.45117746 | 51.22603977 | 0.294005823 |
| homeostatic | 9dpa | 48.66639045 | 35.35251489 | 42.00945267 | -0.459309216 |
| homeostatic | 9dpa | 31.1906094 | 16.49758611 | 23.84409776 | -0.919172996 |
| homeostatic | 9dpa | 188.4518293 | 128.809349 | 158.6305891 | -0.548663451 |
| homeostatic | 9dpa | 84.08679271 | 94.89018791 | 89.48849031 | 0.176387665 |
| homeostatic | 9dpa | 20.43826496 | 23.79147486 | 22.11486991 | 0.222025982 |
| homeostatic | 9dpa | 31.73945034 | 18.66307446 | 25.2012624 | -0.766170143 |
| homeostatic | 9dpa | 172.3109878 | 190.1022849 | 181.2066363 | 0.141077395 |
| homeostatic | 9dpa | 65.43399027 | 58.67631643 | 62.05515335 | -0.158035216 |
| homeostatic | 9dpa | 204.8497082 | 212.8355926 | 208.8426504 | 0.045766606 |
| homeostatic | 9dpa | 166.961521 | 119.4971756 | 143.2293483 | -0.482391641 |
| homeostatic | 9dpa | 22.14927848 | 11.68766141 | 16.91846994 | -0.918332869 |
| homeostatic | 9dpa | 517.9676498 | 539.2705197 | 528.6190847 | 0.059108206 |
| homeostatic | 9dpa | 21.57000543 | 11.42140577 | 16.4957056 | -0.918137912 |
| homeostatic | 9dpa | 24.358081 | 30.03941594 | 27.19874847 | 0.2976017 |
| homeostatic | 9dpa | 41.82299542 | 40.26988507 | 41.04644024 | -0.067593286 |
| homeostatic | 9dpa | 49.92899559 | 32.91779023 | 41.42339291 | -0.601150122 |
| homeostatic | 9dpa | 165.3305351 | 153.8121874 | 159.5713612 | -0.104890284 |

| | | | | | |
|---|---|---|---|---|---|
| homeostatic | 9dpa | 64.80619759 | 60.13961405 | 62.47290582 | -0.106981586 |
| homeostatic | 9dpa | 42.70431605 | 72.73880053 | 57.72155829 | 0.767743711 |
| homeostatic | 9dpa | 69.42146832 | 72.38496204 | 70.90321518 | 0.061664999 |
| homeostatic | 9dpa | 75.05132453 | 65.07460293 | 70.06296373 | -0.206075777 |
| homeostatic | 9dpa | 84.85134254 | 117.1940264 | 101.0226845 | 0.465004992 |
| homeostatic | 9dpa | 28.98565055 | 33.32639644 | 31.1560235 | 0.211502125 |
| homeostatic | 9dpa | 864.5090243 | 888.1233869 | 876.3162056 | 0.039420981 |
| homeostatic | 9dpa | 18.58139991 | 35.02982453 | 26.80561222 | 0.915140762 |
| homeostatic | 9dpa | 219.4391921 | 227.4839656 | 223.4615789 | 0.047139229 |
| homeostatic | 9dpa | 30.95658809 | 28.92556627 | 29.94107718 | -0.096279333 |
| homeostatic | 9dpa | 99.51070234 | 84.62208518 | 92.06639376 | -0.234824462 |
| homeostatic | 9dpa | 1275.948396 | 1314.808649 | 1295.378522 | 0.043676568 |
| homeostatic | 9dpa | 142.1279049 | 153.308567 | 147.718236 | 0.108773918 |
| homeostatic | 9dpa | 535.9759251 | 524.9408982 | 530.4584117 | -0.029303407 |
| homeostatic | 9dpa | 58.75778412 | 64.88405803 | 61.82092107 | 0.140971092 |
| homeostatic | 9dpa | 161.8092411 | 151.598281 | 156.703761 | -0.096921766 |
| homeostatic | 9dpa | 26.34931189 | 30.80489031 | 28.5771011 | 0.224392389 |
| homeostatic | 9dpa | 180.3833195 | 169.8355934 | 175.1094565 | -0.084627615 |
| homeostatic | 9dpa | 41.68104394 | 43.54137003 | 42.61120698 | 0.065104231 |
| homeostatic | 9dpa | 65.83781434 | 69.32866424 | 67.58323929 | 0.058725561 |
| homeostatic | 9dpa | 794.0047886 | 728.1442305 | 761.0745096 | -0.12491586 |
| homeostatic | 9dpa | 52.52172871 | 58.13392197 | 55.32782534 | 0.153922306 |
| homeostatic | 9dpa | 62.88219754 | 67.05634508 | 64.96927131 | 0.078675965 |
| homeostatic | 9dpa | 64.04612877 | 46.29536553 | 55.17074715 | -0.469512502 |
| homeostatic | 9dpa | 905.0819848 | 883.4249108 | 894.2534478 | -0.036419823 |
| homeostatic | 9dpa | 76.42911249 | 78.77410965 | 77.60161107 | 0.049855355 |
| homeostatic | 9dpa | 8.834262371 | 16.66171584 | 12.74798911 | 0.915137441 |
| homeostatic | 9dpa | 271.2425672 | 264.181655 | 267.7121111 | -0.037260773 |
| homeostatic | 9dpa | 57.31548382 | 53.31543529 | 55.31545956 | -0.089322021 |
| homeostatic | 9dpa | 588.8093366 | 575.0416615 | 581.9254991 | -0.030480147 |
| homeostatic | 9dpa | 72.55916845 | 81.90406543 | 77.23161694 | 0.173735989 |
| homeostatic | 9dpa | 29.40098484 | 25.14246901 | 27.27172693 | -0.223474029 |
| homeostatic | 9dpa | 47.40479049 | 37.53173196 | 42.46826122 | -0.338893518 |
| homeostatic | 9dpa | 872.7328418 | 837.4382911 | 855.0855665 | -0.058488546 |
| homeostatic | 9dpa | 32.24948406 | 28.87615607 | 30.56282006 | -0.160118948 |
| homeostatic | 9dpa | 2381.901616 | 2419.82929 | 2400.865453 | 0.024016754 |
| homeostatic | 9dpa | 89.27228137 | 52.92840952 | 71.10034544 | -0.753069897 |
| homeostatic | 9dpa | 43.33104073 | 59.48796592 | 51.40950333 | 0.458469244 |
| homeostatic | 9dpa | 65.10729132 | 62.97340017 | 64.04034574 | -0.048614827 |
| homeostatic | 9dpa | 67.56648654 | 74.4207857 | 70.99363612 | 0.146395745 |
| homeostatic | 9dpa | 199.0556244 | 187.1431315 | 193.099378 | -0.088980603 |
| homeostatic | 9dpa | 122.0742214 | 88.68087839 | 105.3775499 | -0.460332803 |
| homeostatic | 9dpa | 69.47948208 | 66.6332871 | 68.05638459 | -0.068024241 |
| homeostatic | 9dpa | 74.14234921 | 139.2857594 | 106.7140543 | 0.909437148 |
| homeostatic | 9dpa | 42.07180338 | 37.76195548 | 39.91687943 | -0.147983522 |

| | | | | | |
|---|---|---|---|---|---|
| homeostatic | 9dpa | 325.7047275 | 318.0097658 | 321.8572466 | -0.028830993 |
| homeostatic | 9dpa | 181.7257534 | 202.0781423 | 191.9019478 | 0.151107934 |
| homeostatic | 9dpa | 157.5755998 | 153.121348 | 155.3484739 | -0.04315835 |
| homeostatic | 9dpa | 49.97768618 | 51.6522524 | 50.81496929 | 0.063427229 |
| homeostatic | 9dpa | 45.26062099 | 57.4077548 | 51.3341879 | 0.342266335 |
| homeostatic | 9dpa | 63.19101663 | 73.80503973 | 68.49802818 | 0.222316558 |
| homeostatic | 9dpa | 39.14088481 | 59.03702326 | 49.08895403 | 0.592544132 |
| homeostatic | 9dpa | 13.63247155 | 25.63334857 | 19.63291006 | 0.910942693 |
| homeostatic | 9dpa | 79.24981766 | 84.86500906 | 82.05741336 | 0.090631234 |
| homeostatic | 9dpa | 3515.617443 | 3549.986071 | 3532.801757 | 0.014709277 |
| homeostatic | 9dpa | 31.1393256 | 25.47171013 | 28.30551786 | -0.293237722 |
| homeostatic | 9dpa | 105.2982207 | 77.09885957 | 91.19854012 | -0.450284122 |
| homeostatic | 9dpa | 72.95620782 | 47.82412511 | 60.39016646 | -0.610367115 |
| homeostatic | 9dpa | 37.59840095 | 47.05597087 | 42.32718591 | 0.321971982 |
| homeostatic | 9dpa | 18.87872903 | 28.53874934 | 23.70873918 | 0.593040496 |
| homeostatic | 9dpa | 33.93359685 | 63.70606329 | 48.81983007 | 0.908664212 |
| homeostatic | 9dpa | 113.3678484 | 104.6460967 | 109.0069726 | -0.113451503 |
| homeostatic | 9dpa | 113.3678484 | 104.6460967 | 109.0069726 | -0.113451503 |
| homeostatic | 9dpa | 23.60987103 | 26.82236439 | 25.21611771 | 0.182087859 |
| homeostatic | 9dpa | 32.77332437 | 44.68089492 | 38.72710965 | 0.447555408 |
| homeostatic | 9dpa | 32.77332437 | 44.68089492 | 38.72710965 | 0.447555408 |
| homeostatic | 9dpa | 32.77332437 | 44.68089492 | 38.72710965 | 0.447555408 |
| homeostatic | 9dpa | 337.4567231 | 326.8923088 | 332.174516 | -0.051180567 |
| homeostatic | 9dpa | 74.92665365 | 86.34210152 | 80.63437759 | 0.199905937 |
| homeostatic | 9dpa | 29.43922881 | 32.34065993 | 30.88994437 | 0.1427367 |
| homeostatic | 9dpa | 190.3301836 | 153.1974452 | 171.7638144 | -0.313021035 |
| homeostatic | 9dpa | 33.00810426 | 36.13359454 | 34.5708494 | 0.13987582 |
| homeostatic | 9dpa | 273.4325998 | 282.4780557 | 277.9553278 | 0.047876689 |
| homeostatic | 9dpa | 22.90808213 | 31.64107937 | 27.27458075 | 0.464288267 |
| homeostatic | 9dpa | 107.2688018 | 77.2913932 | 92.28009751 | -0.471212053 |
| homeostatic | 9dpa | 89.1777956 | 81.60149718 | 85.38964639 | -0.123625043 |
| homeostatic | 9dpa | 772.6738068 | 796.3592686 | 784.5165377 | 0.042506676 |
| homeostatic | 9dpa | 30.13214233 | 27.08075144 | 28.60644689 | -0.159970468 |
| homeostatic | 9dpa | 18.03993399 | 33.89099928 | 25.96546664 | 0.908090982 |
| homeostatic | 9dpa | 132.7916692 | 129.2898786 | 131.0407739 | -0.036634043 |
| homeostatic | 9dpa | 690.8355184 | 761.3097574 | 726.0726379 | 0.139503296 |
| homeostatic | 9dpa | 38.80339872 | 34.46375576 | 36.63357724 | -0.174112659 |
| homeostatic | 9dpa | 25.07436525 | 42.47369639 | 33.77403082 | 0.760670114 |
| homeostatic | 9dpa | 37.77814556 | 20.16948173 | 28.97381365 | -0.906961824 |
| homeostatic | 9dpa | 94.96113587 | 62.47727408 | 78.71920498 | -0.604937727 |
| homeostatic | 9dpa | 24.26652105 | 12.94425987 | 18.60539046 | -0.907637098 |
| homeostatic | 9dpa | 50.8707683 | 48.05733036 | 49.46404933 | -0.094614176 |
| homeostatic | 9dpa | 125.6753771 | 158.4391207 | 142.0572489 | 0.333552459 |
| homeostatic | 9dpa | 1269.859069 | 1223.129906 | 1246.494488 | -0.053002597 |
| homeostatic | 9dpa | 43.06711155 | 28.90840497 | 35.98775826 | -0.573020018 |

| | | | | | |
|---|---|---|---|---|---|
| homeostatic | 9dpa | 103.2991334 | 100.3158352 | 101.8074843 | -0.047569001 |
| homeostatic | 9dpa | 284.2310794 | 255.4135664 | 269.8223229 | -0.154456745 |
| homeostatic | 9dpa | 16.97103601 | 31.80165507 | 24.38634554 | 0.905956232 |
| homeostatic | 9dpa | 14.43194719 | 24.39782982 | 19.41488851 | 0.754934182 |
| homeostatic | 9dpa | 140.8295749 | 152.3516836 | 146.5906293 | 0.110688313 |
| homeostatic | 9dpa | 441.1466468 | 461.0660998 | 451.1063733 | 0.064651738 |
| homeostatic | 9dpa | 97.86383494 | 135.9561291 | 116.909982 | 0.474063708 |
| homeostatic | 9dpa | 135.1062495 | 172.0779077 | 153.5920786 | 0.348339993 |
| homeostatic | 9dpa | 134.763264 | 128.9103312 | 131.8367976 | -0.059088298 |
| homeostatic | 9dpa | 202.3667652 | 159.4129802 | 180.8898727 | -0.343924102 |
| homeostatic | 9dpa | 64.33893972 | 69.51266881 | 66.92580426 | 0.100394187 |
| homeostatic | 9dpa | 15.33394389 | 28.74719912 | 22.04057151 | 0.904380958 |
| homeostatic | 9dpa | 24.23093277 | 14.32407253 | 19.27750265 | -0.760517852 |
| homeostatic | 9dpa | 161.4332592 | 150.0135102 | 155.7233847 | -0.106436547 |
| homeostatic | 9dpa | 60.84516151 | 64.14984463 | 62.49750307 | 0.085300903 |
| homeostatic | 9dpa | 32.01178103 | 39.85030915 | 35.93104509 | 0.316835426 |
| homeostatic | 9dpa | 127.5482287 | 123.6751006 | 125.6116646 | -0.053103638 |
| homeostatic | 9dpa | 21.29919529 | 25.17865217 | 23.23892373 | 0.250297053 |
| homeostatic | 9dpa | 78.4292748 | 89.54717538 | 83.98822509 | 0.192774959 |
| homeostatic | 9dpa | 15.17803021 | 25.69343505 | 20.43573263 | 0.759518492 |
| homeostatic | 9dpa | 36.61608147 | 32.28829742 | 34.45218945 | -0.17838791 |
| homeostatic | 9dpa | 848.3866343 | 804.8580858 | 826.6223601 | -0.076952147 |
| homeostatic | 9dpa | 43.71283807 | 26.20802651 | 34.96043229 | -0.737118767 |
| homeostatic | 9dpa | 67.3689084 | 74.16578945 | 70.76734893 | 0.137598036 |
| homeostatic | 9dpa | 11.96318932 | 22.38231062 | 17.17274997 | 0.903725305 |
| homeostatic | 9dpa | 162.1489823 | 139.3645377 | 150.75676 | -0.221401106 |
| homeostatic | 9dpa | 65.12317336 | 54.3426164 | 59.73289488 | -0.261358927 |
| homeostatic | 9dpa | 61.39726699 | 83.94773967 | 72.67250333 | 0.450679906 |
| homeostatic | 9dpa | 80.99257932 | 88.55425307 | 84.7734162 | 0.132371503 |
| homeostatic | 9dpa | 23.4433324 | 35.13238571 | 29.28785905 | 0.583656358 |
| homeostatic | 9dpa | 815.2156719 | 850.7678302 | 832.991751 | 0.06224597 |
| homeostatic | 9dpa | 122.9976505 | 155.9444807 | 139.4710656 | 0.342333497 |
| homeostatic | 9dpa | 1133.025561 | 1162.274606 | 1147.650083 | 0.037411061 |
| homeostatic | 9dpa | 286.0342627 | 271.6134939 | 278.8238783 | -0.07870632 |
| homeostatic | 9dpa | 57.95418062 | 38.26574296 | 48.10996179 | -0.598768987 |
| homeostatic | 9dpa | 231.2639358 | 215.9923795 | 223.6281577 | -0.097194 |
| homeostatic | 9dpa | 85.96993242 | 67.52699283 | 76.74846262 | -0.347393488 |
| homeostatic | 9dpa | 116.7722583 | 128.6958296 | 122.734044 | 0.141527981 |
| homeostatic | 9dpa | 148.2509486 | 131.5228532 | 139.8869009 | -0.168857501 |
| homeostatic | 9dpa | 318.3567332 | 335.0995998 | 326.7281665 | 0.07339047 |
| homeostatic | 9dpa | 23.55111731 | 18.86418512 | 21.20765122 | -0.310236888 |
| homeostatic | 9dpa | 63.10114233 | 58.81633289 | 60.95873761 | -0.099373425 |
| homeostatic | 9dpa | 41.63810718 | 38.12377806 | 39.88094262 | -0.126108362 |
| homeostatic | 9dpa | 218.637831 | 236.1069737 | 227.3724024 | 0.111822727 |
| homeostatic | 9dpa | 3447.105309 | 3752.844754 | 3599.975031 | 0.122401356 |

| | | | | | |
|---|---|---|---|---|---|
| homeostatic | 9dpa | 95.2771695 | 63.22731815 | 79.25224383 | -0.591046363 |
| homeostatic | 9dpa | 70.33426402 | 46.01648616 | 58.17537509 | -0.612842072 |
| homeostatic | 9dpa | 13.5112248 | 22.92965513 | 18.22043997 | 0.763359391 |
| homeostatic | 9dpa | 40.34098724 | 21.62278627 | 30.98188676 | -0.8995213 |
| homeostatic | 9dpa | 468.6885323 | 459.7200285 | 464.2042804 | -0.031679481 |
| homeostatic | 9dpa | 45.0193204 | 32.70110587 | 38.86021314 | -0.460122591 |
| homeostatic | 9dpa | 60.68983315 | 55.88581721 | 58.28782518 | -0.108791226 |
| homeostatic | 9dpa | 178.1250127 | 185.0061702 | 181.5655914 | 0.04482329 |
| homeostatic | 9dpa | 999.1048211 | 971.6819318 | 985.3933765 | -0.041731144 |
| homeostatic | 9dpa | 36.67521921 | 24.20979099 | 30.4425051 | -0.600014666 |
| homeostatic | 9dpa | 14.29886344 | 24.2643968 | 19.28163012 | 0.764934953 |
| homeostatic | 9dpa | 9.98403577 | 18.62191771 | 14.30297674 | 0.900109435 |
| homeostatic | 9dpa | 63.93057605 | 56.28938781 | 60.10998193 | -0.182690365 |
| homeostatic | 9dpa | 44.72997068 | 67.13710664 | 55.93353866 | 0.585913176 |
| homeostatic | 9dpa | 1733.356512 | 1759.704347 | 1746.53043 | 0.022564319 |
| homeostatic | 9dpa | 21.90181545 | 32.82268753 | 27.36225149 | 0.581748251 |
| homeostatic | 9dpa | 22.45667797 | 30.65256318 | 26.55462057 | 0.446171042 |
| homeostatic | 9dpa | 123.5728398 | 131.3465352 | 127.4596875 | 0.084748027 |
| homeostatic | 9dpa | 911.53377 | 979.5497478 | 945.5417589 | 0.104526521 |
| homeostatic | 9dpa | 21.50738483 | 26.97999227 | 24.24368855 | 0.328852842 |
| homeostatic | 9dpa | 32.98866098 | 24.01971291 | 28.50418695 | -0.454875307 |
| homeostatic | 9dpa | 125.5327598 | 173.1827461 | 149.3577529 | 0.464090268 |
| homeostatic | 9dpa | 52.7755748 | 48.396837 | 50.5862059 | -0.136344531 |
| homeostatic | 9dpa | 33.41423226 | 30.73345429 | 32.07384327 | -0.101090633 |
| homeostatic | 9dpa | 158.5736775 | 153.6491967 | 156.1114371 | -0.050389634 |
| homeostatic | 9dpa | 257.6749783 | 264.0995501 | 260.8872642 | 0.032760135 |
| homeostatic | 9dpa | 40.4439414 | 27.21360603 | 33.82877372 | -0.571164209 |
| homeostatic | 9dpa | 46.83859037 | 43.31422229 | 45.07640633 | -0.100909162 |
| homeostatic | 9dpa | 28.27932287 | 18.96438799 | 23.62185543 | -0.578401277 |
| homeostatic | 9dpa | 1003.809262 | 561.3208852 | 782.5650736 | -0.838792979 |
| homeostatic | 9dpa | 307.3747922 | 296.3498991 | 301.8623457 | -0.051326364 |
| homeostatic | 9dpa | 72.76348322 | 48.53554274 | 60.64951298 | -0.584661179 |
| homeostatic | 9dpa | 1009.565112 | 1337.193466 | 1173.379289 | 0.40543556 |
| homeostatic | 9dpa | 1009.565112 | 1337.193466 | 1173.379289 | 0.40543556 |
| homeostatic | 9dpa | 1009.565112 | 1337.193466 | 1173.379289 | 0.40543556 |
| homeostatic | 9dpa | 29.45134577 | 21.62522961 | 25.53828769 | -0.441009696 |
| homeostatic | 9dpa | 40.53752162 | 43.34557705 | 41.94154934 | 0.096334975 |
| homeostatic | 9dpa | 31.90430674 | 28.0127959 | 29.95855132 | -0.17545226 |
| homeostatic | 9dpa | 78.43795825 | 71.42979168 | 74.93387496 | -0.131750586 |
| homeostatic | 9dpa | 19.84391774 | 24.86031597 | 22.35211685 | 0.320506545 |
| homeostatic | 9dpa | 35.76600876 | 32.97615917 | 34.37108397 | -0.124630176 |
| homeostatic | 9dpa | 21.73233161 | 14.59327606 | 18.16280383 | -0.5705629 |
| homeostatic | 9dpa | 36.48580634 | 40.36998761 | 38.42789698 | 0.146812672 |
| homeostatic | 9dpa | 138.130976 | 142.4681164 | 140.2995462 | 0.040219275 |
| homeostatic | 9dpa | 59.41461995 | 35.519875 | 47.46724748 | -0.742069297 |

| | | | | | |
|---|---|---|---|---|---|
| homeostatic | 9dpa | 1048.013347 | 1015.396711 | 1031.705029 | -0.046608026 |
| homeostatic | 9dpa | 25.27963391 | 46.95466816 | 36.11715103 | 0.893480574 |
| homeostatic | 9dpa | 49.87925447 | 55.51945848 | 52.69935647 | 0.161123884 |
| homeostatic | 9dpa | 106.3565893 | 77.25117041 | 91.80387984 | -0.461281843 |
| homeostatic | 9dpa | 95.31592963 | 63.75573848 | 79.53583406 | -0.580027334 |
| homeostatic | 9dpa | 437.535972 | 253.6051667 | 345.5705694 | -0.786983312 |
| homeostatic | 9dpa | 16.03883691 | 8.629506581 | 12.33417174 | -0.895352328 |
| homeostatic | 9dpa | 19.83684833 | 11.67521479 | 15.75603156 | -0.765162411 |
| homeostatic | 9dpa | 39.47799567 | 28.84605006 | 34.16202286 | -0.448534323 |
| homeostatic | 9dpa | 74.93033395 | 69.60211032 | 72.26622213 | -0.104207872 |
| homeostatic | 9dpa | 35.65668205 | 53.99370082 | 44.82519144 | 0.598271099 |
| homeostatic | 9dpa | 339.496786 | 324.9856828 | 332.2412344 | -0.062893645 |
| homeostatic | 9dpa | 51.49818961 | 49.87442101 | 50.68630531 | -0.061468652 |
| homeostatic | 9dpa | 270.9442911 | 255.6287476 | 263.2865193 | -0.086526202 |
| homeostatic | 9dpa | 70.99434352 | 76.08690617 | 73.54062485 | 0.103619832 |
| homeostatic | 9dpa | 112.3311622 | 131.3546936 | 121.8429279 | 0.225478812 |
| homeostatic | 9dpa | 4636.595601 | 4512.258845 | 4574.427223 | -0.038840198 |
| homeostatic | 9dpa | 440.4381855 | 426.4668348 | 433.4525101 | -0.045358517 |
| homeostatic | 9dpa | 195.3764185 | 217.8507875 | 206.613603 | 0.156940209 |
| homeostatic | 9dpa | 257.220326 | 237.9697333 | 247.5950296 | -0.111661844 |
| homeostatic | 9dpa | 8.624624859 | 16.01894826 | 12.32178656 | 0.893141853 |
| homeostatic | 9dpa | 60.82227739 | 51.35029455 | 56.08628597 | -0.246489526 |
| homeostatic | 9dpa | 88.34105779 | 93.29796729 | 90.81951254 | 0.072855194 |
| homeostatic | 9dpa | 55.57995652 | 59.28344574 | 57.43170113 | 0.087885041 |
| homeostatic | 9dpa | 105.9343261 | 81.60243341 | 93.76837973 | -0.376952627 |
| homeostatic | 9dpa | 54.43807321 | 61.62631372 | 58.03219346 | 0.174013819 |
| homeostatic | 9dpa | 1199.024164 | 1084.152294 | 1141.588229 | -0.145805178 |
| homeostatic | 9dpa | 28.95714667 | 43.18776671 | 36.07245669 | 0.576324201 |
| homeostatic | 9dpa | 4898.29821 | 5027.305101 | 4962.801655 | 0.037984156 |
| homeostatic | 9dpa | 15.57996749 | 28.88438651 | 22.232177 | 0.890552618 |
| homeostatic | 9dpa | 101.9501655 | 86.96751589 | 94.45884067 | -0.230745946 |
| homeostatic | 9dpa | 89.94397136 | 124.138822 | 107.0413967 | 0.464644143 |
| homeostatic | 9dpa | 404.6730364 | 420.384719 | 412.5288777 | 0.052620099 |
| homeostatic | 9dpa | 394.8728344 | 384.0174606 | 389.4451475 | -0.037869867 |
| homeostatic | 9dpa | 39.84495456 | 30.82068928 | 35.33282192 | -0.371308993 |
| homeostatic | 9dpa | 88.59578592 | 97.94472035 | 93.27025314 | 0.146057718 |
| homeostatic | 9dpa | 340.2011525 | 376.4836978 | 358.3424251 | 0.145304212 |
| homeostatic | 9dpa | 40.04508982 | 24.09792516 | 32.07150749 | -0.732073404 |
| homeostatic | 9dpa | 177.7225342 | 161.5816276 | 169.6520809 | -0.140672996 |
| homeostatic | 9dpa | 27.28078874 | 30.71908473 | 28.99993674 | 0.175798891 |
| homeostatic | 9dpa | 177.7562051 | 170.3139086 | 174.0350569 | -0.055771258 |
| homeostatic | 9dpa | 16.94553405 | 9.167946242 | 13.05674014 | -0.889704296 |
| homeostatic | 9dpa | 482.3902127 | 478.1007068 | 480.2454598 | -0.019393227 |
| homeostatic | 9dpa | 4421.358002 | 4297.397886 | 4359.377944 | -0.041072141 |
| homeostatic | 9dpa | 42.15796489 | 31.20522314 | 36.68159402 | -0.43328056 |

| | | | | | |
|---|---|---|---|---|---|
| homeostatic | 9dpa | 75.65780344 | 80.46380797 | 78.0608057 | 0.087331759 |
| homeostatic | 9dpa | 240.0828636 | 221.3915677 | 230.7372156 | -0.114287339 |
| homeostatic | 9dpa | 57.2677061 | 48.54702662 | 52.90736636 | -0.237155994 |
| homeostatic | 9dpa | 186.4323688 | 191.3808252 | 188.906597 | 0.035684113 |
| homeostatic | 9dpa | 45.41959275 | 47.83964213 | 46.62961744 | 0.089873568 |
| homeostatic | 9dpa | 120.4555081 | 108.2600842 | 114.3577961 | -0.154348779 |
| homeostatic | 9dpa | 22.18674616 | 40.99036798 | 31.58855707 | 0.886763994 |
| homeostatic | 9dpa | 56.41739661 | 53.13167108 | 54.77453385 | -0.097451243 |
| homeostatic | 9dpa | 46.63525646 | 31.04305865 | 38.83915755 | -0.587436377 |
| homeostatic | 9dpa | 41.13142766 | 37.71891286 | 39.42517026 | -0.113711459 |
| homeostatic | 9dpa | 28.63839521 | 47.70840058 | 38.1733979 | 0.735128239 |
| homeostatic | 9dpa | 15.02354008 | 27.77406979 | 21.39880493 | 0.88708135 |
| homeostatic | 9dpa | 239.8709959 | 247.8189923 | 243.8449941 | 0.041361528 |
| homeostatic | 9dpa | 149.0965218 | 109.5498735 | 129.3231977 | -0.443681879 |
| homeostatic | 9dpa | 26.06200368 | 19.47934878 | 22.77067623 | -0.416193246 |
| homeostatic | 9dpa | 155.0470977 | 168.5412139 | 161.7941558 | 0.121718131 |
| homeostatic | 9dpa | 31.21065372 | 38.63874381 | 34.92469876 | 0.30746257 |
| homeostatic | 9dpa | 182.4203261 | 144.9868785 | 163.7036023 | -0.332593262 |
| homeostatic | 9dpa | 80.4974042 | 86.02200814 | 83.25970617 | 0.084813382 |
| homeostatic | 9dpa | 149.4075578 | 118.8286308 | 134.1180943 | -0.331537236 |
| homeostatic | 9dpa | 28.96477943 | 35.34572349 | 32.15525146 | 0.290626161 |
| homeostatic | 9dpa | 190.9114508 | 196.671311 | 193.7913809 | 0.036377711 |
| homeostatic | 9dpa | 15.58987477 | 28.78642624 | 22.1881505 | 0.88513192 |
| homeostatic | 9dpa | 38.28258302 | 23.14937673 | 30.71597988 | -0.725281121 |
| homeostatic | 9dpa | 84.35588813 | 105.9332658 | 95.14457698 | 0.328141787 |
| homeostatic | 9dpa | 48.52252178 | 38.94272251 | 43.73262215 | -0.318605424 |
| homeostatic | 9dpa | 20.2884954 | 11.00153549 | 15.64501544 | -0.885850073 |
| homeostatic | 9dpa | 30.43268519 | 34.24504652 | 32.33886586 | 0.176302952 |
| homeostatic | 9dpa | 682.5495588 | 704.6572707 | 693.6034147 | 0.043066848 |
| homeostatic | 9dpa | 23.57070283 | 13.93610315 | 18.75340299 | -0.758911983 |
| homeostatic | 9dpa | 35.19537383 | 30.59732404 | 32.89634893 | -0.200005588 |
| homeostatic | 9dpa | 39.66880712 | 35.91780846 | 37.79330779 | -0.13409776 |
| homeostatic | 9dpa | 20.55890849 | 25.27557072 | 22.91723961 | 0.295722164 |
| homeostatic | 9dpa | 67.44091513 | 90.60704357 | 79.02397935 | 0.426305123 |
| homeostatic | 9dpa | 575.1457863 | 562.0751385 | 568.6104624 | -0.034851314 |
| homeostatic | 9dpa | 26.15262319 | 14.17448693 | 20.16355506 | -0.88394323 |
| homeostatic | 9dpa | 191.0264896 | 182.0031307 | 186.5148102 | -0.071812383 |
| homeostatic | 9dpa | 181.1975144 | 205.2479826 | 193.2227485 | 0.181417427 |
| homeostatic | 9dpa | 27.90689207 | 20.8603242 | 24.38360813 | -0.421471088 |
| homeostatic | 9dpa | 38.56882936 | 47.03510103 | 42.80196519 | 0.287279004 |
| homeostatic | 9dpa | 59.89940014 | 62.97148912 | 61.43544463 | 0.067810476 |
| homeostatic | 9dpa | 64.82587177 | 55.08453442 | 59.9552031 | -0.230886685 |
| homeostatic | 9dpa | 55.17961941 | 29.94946402 | 42.56454171 | -0.882014279 |
| homeostatic | 9dpa | 42.74434368 | 34.32166642 | 38.53300505 | -0.313143826 |
| homeostatic | 9dpa | 60.77745647 | 56.89130577 | 58.83438112 | -0.099936071 |

| | | | | | |
|---|---|---|---|---|---|
| homeostatic | 9dpa | 106.4953335 | 93.36630439 | 99.93081894 | -0.18823433 |
| homeostatic | 9dpa | 47.25087837 | 34.62392902 | 40.93740369 | -0.448171942 |
| homeostatic | 9dpa | 166.5158908 | 136.7092743 | 151.6125825 | -0.283445366 |
| homeostatic | 9dpa | 43.48624264 | 64.25872617 | 53.8724844 | 0.563665054 |
| homeostatic | 9dpa | 18.83684191 | 26.18971436 | 22.51327813 | 0.472775897 |
| homeostatic | 9dpa | 82.95583868 | 107.5674113 | 95.26162501 | 0.375774231 |
| homeostatic | 9dpa | 209.9301795 | 214.8996676 | 212.4149236 | 0.03377157 |
| homeostatic | 9dpa | 182.9791857 | 205.5382695 | 194.2587276 | 0.166927971 |
| homeostatic | 9dpa | 225.6626942 | 243.7661068 | 234.7144005 | 0.11186897 |
| homeostatic | 9dpa | 24.45818346 | 40.77007461 | 32.61412903 | 0.737048303 |
| homeostatic | 9dpa | 37.44907127 | 39.10416218 | 38.27661673 | 0.064052255 |
| homeostatic | 9dpa | 577.0036751 | 612.4488355 | 594.7262553 | 0.086881383 |
| homeostatic | 9dpa | 53.53969494 | 65.79470841 | 59.66720168 | 0.299767068 |
| homeostatic | 9dpa | 308.4737834 | 326.5115097 | 317.4926466 | 0.083451934 |
| homeostatic | 9dpa | 68.56039223 | 76.10023055 | 72.33031139 | 0.148853492 |
| homeostatic | 9dpa | 28327.51922 | 27375.99866 | 27851.75894 | -0.049225926 |
| homeostatic | 9dpa | 75589.5749 | 78915.61756 | 77252.59623 | 0.062127312 |
| homeostatic | 9dpa | 29.26751022 | 27.37831049 | 28.32291036 | -0.102016313 |
| homeostatic | 9dpa | 37.38218449 | 35.28294961 | 36.33256705 | -0.072098728 |
| homeostatic | 9dpa | 491.4972403 | 461.01184 | 476.2545401 | -0.090771695 |
| homeostatic | 9dpa | 1646.559939 | 1613.899907 | 1630.229923 | -0.027260836 |
| homeostatic | 9dpa | 106.7051399 | 102.678846 | 104.691993 | -0.05779082 |
| homeostatic | 9dpa | 29.31645485 | 17.57598903 | 23.44622194 | -0.737338359 |
| homeostatic | 9dpa | 38.20525428 | 40.57202003 | 39.38863716 | 0.075129786 |
| homeostatic | 9dpa | 40.37781779 | 42.37325911 | 41.37553845 | 0.071046864 |
| homeostatic | 9dpa | 16.64005962 | 30.61937034 | 23.62971498 | 0.880251817 |
| homeostatic | 9dpa | 387.471324 | 398.4692014 | 392.9702627 | 0.043173253 |
| homeostatic | 9dpa | 139.3459266 | 146.2355818 | 142.7907542 | 0.061802112 |
| homeostatic | 9dpa | 314.4357305 | 349.3191861 | 331.8774583 | 0.150420123 |
| homeostatic | 9dpa | 125.538894 | 134.3531496 | 129.9460218 | 0.097608419 |
| homeostatic | 9dpa | 92.98861972 | 95.49731565 | 94.24296769 | 0.046489121 |
| homeostatic | 9dpa | 215.9657274 | 223.3809106 | 219.673319 | 0.053980215 |
| homeostatic | 9dpa | 328.8029849 | 336.7196488 | 332.7613169 | 0.036434967 |
| homeostatic | 9dpa | 2076.096493 | 2111.863784 | 2093.980138 | 0.025643079 |
| homeostatic | 9dpa | 101.9919396 | 109.3009856 | 105.6464626 | 0.090919982 |
| homeostatic | 9dpa | 83.49039366 | 91.54352238 | 87.51695802 | 0.13367882 |
| homeostatic | 9dpa | 44.08183013 | 29.26365043 | 36.67274028 | -0.588928002 |
| homeostatic | 9dpa | 55.19269221 | 40.66675593 | 47.92972407 | -0.439444575 |
| homeostatic | 9dpa | 156.0660436 | 166.8220126 | 161.4440281 | 0.09198342 |
| homeostatic | 9dpa | 29.65315472 | 36.61995559 | 33.13655515 | 0.306292514 |
| homeostatic | 9dpa | 65.76438235 | 61.79557244 | 63.7799774 | -0.088487207 |
| homeostatic | 9dpa | 31.69941204 | 17.24378867 | 24.47160035 | -0.876984132 |
| homeostatic | 9dpa | 88.41090237 | 64.63086504 | 76.52088371 | -0.453427364 |
| homeostatic | 9dpa | 66.14324061 | 70.262941 | 68.2030908 | 0.086683694 |
| homeostatic | 9dpa | 40.26558284 | 44.48083522 | 42.37320903 | 0.142583942 |

| | | | | | |
|---|---|---|---|---|---|
| homeostatic | 9dpa | 21.70026189 | 28.73402231 | 25.2171421 | 0.408997868 |
| homeostatic | 9dpa | 5768.075143 | 5627.45361 | 5697.764376 | -0.035280035 |
| homeostatic | 9dpa | 43.51167737 | 32.48044358 | 37.99606047 | -0.418724738 |
| homeostatic | 9dpa | 72.24874867 | 68.5569489 | 70.40284879 | -0.074712989 |
| homeostatic | 9dpa | 156.2387801 | 147.5137153 | 151.8762477 | -0.083008975 |
| homeostatic | 9dpa | 7.89247112 | 14.51987015 | 11.20617064 | 0.878477614 |
| homeostatic | 9dpa | 72.8587571 | 62.36092403 | 67.60984056 | -0.22121279 |
| homeostatic | 9dpa | 50.95405583 | 27.80943693 | 39.38174638 | -0.875167647 |
| homeostatic | 9dpa | 23.74685856 | 12.94425987 | 18.34555922 | -0.876423675 |
| homeostatic | 9dpa | 26.83981308 | 24.57070471 | 25.70525889 | -0.111036976 |
| homeostatic | 9dpa | 33.72301802 | 31.38391689 | 32.55346746 | -0.078188701 |
| homeostatic | 9dpa | 75.59743649 | 82.87177197 | 79.23460423 | 0.126842532 |
| homeostatic | 9dpa | 53.14870417 | 57.21787595 | 55.18329006 | 0.103738771 |
| homeostatic | 9dpa | 31.85291655 | 28.35575461 | 30.10433558 | -0.175524525 |
| homeostatic | 9dpa | 23.59077204 | 28.37589497 | 25.9833335 | 0.262308602 |
| homeostatic | 9dpa | 40.51149068 | 37.25613053 | 38.88381061 | -0.115249555 |
| homeostatic | 9dpa | 41.3339608 | 43.61463702 | 42.47429891 | 0.068771776 |
| homeostatic | 9dpa | 41.1489972 | 75.3610222 | 58.2550097 | 0.873030452 |
| homeostatic | 9dpa | 439.4261438 | 450.6757379 | 445.0509409 | 0.040519891 |
| homeostatic | 9dpa | 2667.728839 | 2570.57755 | 2619.153195 | -0.05380327 |
| homeostatic | 9dpa | 93.9014538 | 56.95873219 | 75.43009299 | -0.721094437 |
| homeostatic | 9dpa | 302.3951075 | 309.2850697 | 305.8400886 | 0.032013054 |
| homeostatic | 9dpa | 45.37840998 | 38.90887645 | 42.14364322 | -0.229626478 |
| homeostatic | 9dpa | 92.97387406 | 97.21943816 | 95.09665611 | 0.067123274 |
| homeostatic | 9dpa | 19.08221444 | 26.31572877 | 22.6989716 | 0.462388201 |
| homeostatic | 9dpa | 109.7284671 | 117.9158346 | 113.8221508 | 0.104089172 |
| homeostatic | 9dpa | 318.02669 | 349.732606 | 333.879648 | 0.138588436 |
| homeostatic | 9dpa | 332.6797303 | 366.1817667 | 349.4307485 | 0.138407013 |
| homeostatic | 9dpa | 459.6921321 | 604.7439319 | 532.218032 | 0.39551126 |
| homeostatic | 9dpa | 23.68635326 | 17.298589 | 20.49247113 | -0.450745215 |
| homeostatic | 9dpa | 222.7959112 | 235.5455792 | 229.1707452 | 0.077106758 |
| homeostatic | 9dpa | 56.38881035 | 37.63142398 | 47.01011717 | -0.582744142 |
| homeostatic | 9dpa | 52.53846026 | 65.55624043 | 59.04735035 | 0.321216623 |
| homeostatic | 9dpa | 48.72015072 | 60.37434238 | 54.54724655 | 0.305746585 |
| homeostatic | 9dpa | 56.91579166 | 54.15999724 | 55.53789445 | -0.07800084 |
| homeostatic | 9dpa | 141.0400707 | 110.4329208 | 125.7364958 | -0.352635882 |
| homeostatic | 9dpa | 25.69561384 | 31.66577076 | 28.6806923 | 0.299989561 |
| homeostatic | 9dpa | 244.2825774 | 233.5873294 | 238.9349534 | -0.061234995 |
| homeostatic | 9dpa | 80.20237109 | 87.16724563 | 83.68480836 | 0.124984525 |
| homeostatic | 9dpa | 344.560366 | 370.9573078 | 357.7588369 | 0.103657022 |
| homeostatic | 9dpa | 27.37903353 | 14.97473201 | 21.17688277 | -0.871589463 |
| homeostatic | 9dpa | 90.26103756 | 101.2389268 | 95.74998218 | 0.1657454 |
| homeostatic | 9dpa | 268.8311779 | 274.8586306 | 271.8449043 | 0.02790815 |
| homeostatic | 9dpa | 28.18097087 | 24.71264623 | 26.44680855 | -0.185007217 |
| homeostatic | 9dpa | 299.49966 | 292.2862363 | 295.8929481 | -0.039219525 |

| | | | | | |
|---|---|---|---|---|---|
| homeostatic | 9dpa | 40.95892247 | 27.93536786 | 34.44714517 | -0.551942504 |
| homeostatic | 9dpa | 171.63461 | 176.3940402 | 174.0143251 | 0.034553963 |
| homeostatic | 9dpa | 40.67518365 | 60.55161274 | 50.61339819 | 0.573418743 |
| homeostatic | 9dpa | 124.9507564 | 136.7217232 | 130.8362398 | 0.128884011 |
| homeostatic | 9dpa | 126.6011787 | 94.0582003 | 110.3296895 | -0.427990097 |
| homeostatic | 9dpa | 76.28113524 | 59.42624576 | 67.8536905 | -0.362159202 |
| homeostatic | 9dpa | 24.50092611 | 32.7598794 | 28.63040276 | 0.418554825 |
| homeostatic | 9dpa | 97.32579756 | 95.39184023 | 96.3588189 | -0.043600715 |
| homeostatic | 9dpa | 25.4034914 | 34.75124421 | 30.07736781 | 0.448879954 |
| homeostatic | 9dpa | 655.2197177 | 679.6489505 | 667.4343341 | 0.052179783 |
| homeostatic | 9dpa | 70.65809756 | 42.74307344 | 56.7005855 | -0.725718469 |
| homeostatic | 9dpa | 43.04236832 | 52.46899668 | 47.7556825 | 0.286610905 |
| homeostatic | 9dpa | 75.43711261 | 68.66305788 | 72.05008525 | -0.134558386 |
| homeostatic | 9dpa | 21.91871226 | 24.76305751 | 23.34088489 | 0.173986962 |
| homeostatic | 9dpa | 50.63856107 | 47.31633151 | 48.97744629 | -0.087467721 |
| homeostatic | 9dpa | 136.8085589 | 196.4714655 | 166.6400122 | 0.521943414 |
| homeostatic | 9dpa | 19.36658861 | 31.84402446 | 25.60530654 | 0.71781959 |
| homeostatic | 9dpa | 55.27397785 | 41.4312449 | 48.35261137 | -0.414089942 |
| homeostatic | 9dpa | 520.5490697 | 507.0124645 | 513.7807671 | -0.0358022 |
| homeostatic | 9dpa | 60.84298783 | 64.14476188 | 62.49387485 | 0.068593317 |
| homeostatic | 9dpa | 138.5230431 | 130.804893 | 134.663968 | -0.080115146 |
| homeostatic | 9dpa | 620.7203196 | 638.7268854 | 629.7236025 | 0.040036826 |
| homeostatic | 9dpa | 48.75015832 | 44.31222746 | 46.53119289 | -0.125745409 |
| homeostatic | 9dpa | 59.22434407 | 32.48755419 | 45.85594913 | -0.867090257 |
| homeostatic | 9dpa | 48.21901093 | 54.33111512 | 51.27506302 | 0.165275527 |
| homeostatic | 9dpa | 38.16456368 | 35.04348015 | 36.60402192 | -0.122332226 |
| homeostatic | 9dpa | 131.3714456 | 95.3543181 | 113.3628818 | -0.461825859 |
| homeostatic | 9dpa | 2054.498865 | 2001.667324 | 2028.083095 | -0.036488072 |
| homeostatic | 9dpa | 27.20049552 | 16.51143301 | 21.85596427 | -0.7212842 |
| homeostatic | 9dpa | 19.46040778 | 14.48398672 | 16.97219725 | -0.428795991 |
| homeostatic | 9dpa | 15.44832951 | 19.58350402 | 17.51591677 | 0.344735698 |
| homeostatic | 9dpa | 30.7579977 | 18.62191771 | 24.6899577 | -0.723851684 |
| homeostatic | 9dpa | 586.3920782 | 608.5932947 | 597.4926865 | 0.05528761 |
| homeostatic | 9dpa | 199.6404225 | 195.8428777 | 197.7416501 | -0.030210116 |
| homeostatic | 9dpa | 23.03841107 | 28.53091045 | 25.78466076 | 0.310065417 |
| homeostatic | 9dpa | 24.85016627 | 41.01215265 | 32.93115946 | 0.722428774 |
| homeostatic | 9dpa | 80.69553715 | 97.7246209 | 89.21007902 | 0.276626717 |
| homeostatic | 9dpa | 91.3714202 | 67.22384183 | 79.29763101 | -0.442043026 |
| homeostatic | 9dpa | 23.35795089 | 12.83512474 | 18.09653781 | -0.866518818 |
| homeostatic | 9dpa | 231.1514635 | 207.8971456 | 219.5243045 | -0.151883524 |
| homeostatic | 9dpa | 24.04102188 | 13.19806889 | 18.61954538 | -0.866142269 |
| homeostatic | 9dpa | 31.69961086 | 21.58014397 | 26.63987742 | -0.553281943 |
| homeostatic | 9dpa | 54.04723746 | 29.695655 | 41.87144623 | -0.864518003 |
| homeostatic | 9dpa | 33.14679739 | 35.58592454 | 34.36636097 | 0.091516432 |
| homeostatic | 9dpa | 15.84970602 | 28.86938408 | 22.35954505 | 0.865363087 |

| | | | | | |
|---|---|---|---|---|---|
| homeostatic | 9dpa | 57.2193489 | 34.97892495 | 46.09913692 | -0.709984656 |
| homeostatic | 9dpa | 8.874698462 | 16.17166538 | 12.52318192 | 0.866601431 |
| homeostatic | 9dpa | 81.56038232 | 148.3816948 | 114.9710386 | 0.863062333 |
| homeostatic | 9dpa | 50.15063649 | 53.07160097 | 51.61111873 | 0.0750508 |
| homeostatic | 9dpa | 216.5906368 | 235.1577331 | 225.874185 | 0.114891332 |
| homeostatic | 9dpa | 25.24468525 | 18.65531465 | 21.94999995 | -0.435099489 |
| homeostatic | 9dpa | 193.7807788 | 119.3065371 | 156.543658 | -0.699974633 |
| homeostatic | 9dpa | 46.06292646 | 52.83099466 | 49.44696056 | 0.191373172 |
| homeostatic | 9dpa | 229.6102263 | 185.6742479 | 207.6422371 | -0.306865348 |
| homeostatic | 9dpa | 41.11143375 | 22.6142674 | 31.86285057 | -0.863717937 |
| homeostatic | 9dpa | 47.20695374 | 34.9551795 | 41.08106662 | -0.436162948 |
| homeostatic | 9dpa | 1490.189833 | 1522.702344 | 1506.446089 | 0.032933507 |
| homeostatic | 9dpa | 109.1203787 | 114.3111417 | 111.7157602 | 0.07399819 |
| homeostatic | 9dpa | 279.7063124 | 269.3814808 | 274.5438966 | -0.053405482 |
| homeostatic | 9dpa | 15.57996749 | 28.32041747 | 21.95019248 | 0.863945113 |
| homeostatic | 9dpa | 337.1243542 | 261.6769391 | 299.4006467 | -0.365653511 |
| homeostatic | 9dpa | 24.34051534 | 27.81607823 | 26.07829679 | 0.1795945 |
| homeostatic | 9dpa | 43.60186288 | 32.28475599 | 37.94330943 | -0.435732932 |
| homeostatic | 9dpa | 40.6521498 | 37.02458297 | 38.83836638 | -0.124849381 |
| homeostatic | 9dpa | 161.1556372 | 145.1141986 | 153.1349179 | -0.152810728 |
| homeostatic | 9dpa | 63.32638517 | 38.45804193 | 50.89221355 | -0.719211263 |
| homeostatic | 9dpa | 27.78879784 | 25.72553386 | 26.75716585 | -0.115098747 |
| homeostatic | 9dpa | 68.47389432 | 72.7547147 | 70.61430451 | 0.089008213 |
| homeostatic | 9dpa | 168.9350605 | 163.0196066 | 165.9773335 | -0.050631811 |
| homeostatic | 9dpa | 52.08254235 | 76.49525711 | 64.28889973 | 0.554951647 |
| homeostatic | 9dpa | 171.3405328 | 181.7995238 | 176.5700283 | 0.084094388 |
| homeostatic | 9dpa | 20.72136055 | 27.84928973 | 24.28532514 | 0.425926482 |
| homeostatic | 9dpa | 2330.226116 | 2368.685959 | 2349.456038 | 0.022928936 |
| homeostatic | 9dpa | 177.0323147 | 255.1780104 | 216.1051626 | 0.527381068 |
| homeostatic | 9dpa | 43.42846977 | 35.57220837 | 39.50033907 | -0.291394628 |
| homeostatic | 9dpa | 228.5159997 | 235.4359623 | 231.975981 | 0.039713383 |
| homeostatic | 9dpa | 41.03775026 | 27.85290178 | 34.44532602 | -0.558771805 |
| homeostatic | 9dpa | 106.5324805 | 94.04432459 | 100.2884025 | -0.177086747 |
| homeostatic | 9dpa | 279.090382 | 284.7407115 | 281.9155468 | 0.028190448 |
| homeostatic | 9dpa | 73.09144601 | 69.46230871 | 71.27687736 | -0.065289694 |
| homeostatic | 9dpa | 626.3598688 | 617.7594328 | 622.0596508 | -0.017724632 |
| homeostatic | 9dpa | 31.00063053 | 34.46216838 | 32.73139945 | 0.140591322 |
| homeostatic | 9dpa | 139.3199841 | 133.0320753 | 136.1760297 | -0.071384843 |
| homeostatic | 9dpa | 56.08894519 | 53.71585979 | 54.90240249 | -0.072202777 |
| homeostatic | 9dpa | 43.70258054 | 40.51617122 | 42.10937588 | -0.11452565 |
| homeostatic | 9dpa | 20.8775053 | 26.69954262 | 23.78852396 | 0.35291559 |
| homeostatic | 9dpa | 60.00369967 | 55.17093704 | 57.58731836 | -0.115507816 |
| homeostatic | 9dpa | 36.38988011 | 49.65679798 | 43.02333905 | 0.447858115 |
| homeostatic | 9dpa | 12.36613748 | 18.3054876 | 15.33581254 | 0.563428411 |
| homeostatic | 9dpa | 35.3620219 | 38.91113069 | 37.1365763 | 0.127588378 |

| | | | | | |
|---|---|---|---|---|---|
| homeostatic | 9dpa | 36.48190933 | 34.43334452 | 35.45762693 | -0.079741019 |
| homeostatic | 9dpa | 2589.813565 | 2616.939299 | 2603.376432 | 0.015058958 |
| homeostatic | 9dpa | 47.29632987 | 85.79396668 | 66.54514828 | 0.85929086 |
| homeostatic | 9dpa | 558.0330284 | 549.1107424 | 553.5718854 | -0.026303565 |
| homeostatic | 9dpa | 45.62604721 | 41.82380421 | 43.72492571 | -0.120182183 |
| homeostatic | 9dpa | 304.9823385 | 301.307814 | 303.1450762 | -0.023144658 |
| homeostatic | 9dpa | 7.441472771 | 13.5516619 | 10.49656734 | 0.862974918 |
| homeostatic | 9dpa | 32.7204251 | 36.03006411 | 34.37524461 | 0.138297367 |
| homeostatic | 9dpa | 50.51617828 | 82.97093927 | 66.74355877 | 0.716597333 |
| homeostatic | 9dpa | 30.32529386 | 50.06314474 | 40.1942193 | 0.724385967 |
| homeostatic | 9dpa | 483.651084 | 518.8216057 | 501.2363448 | 0.101120707 |
| homeostatic | 9dpa | 56.21385274 | 46.03063379 | 51.12224327 | -0.28830377 |
| homeostatic | 9dpa | 11879.0065 | 12480.5463 | 12179.7764 | 0.071180869 |
| homeostatic | 9dpa | 2183.711739 | 2147.981204 | 2165.846471 | -0.023340944 |
| homeostatic | 9dpa | 90.41167721 | 72.92825498 | 81.6699661 | -0.309734992 |
| homeostatic | 9dpa | 101.5034339 | 105.0275892 | 103.2655116 | 0.056648693 |
| homeostatic | 9dpa | 167.4536675 | 172.6679007 | 170.0607841 | 0.047847057 |
| homeostatic | 9dpa | 78.10977825 | 63.26535546 | 70.68756686 | -0.303691885 |
| homeostatic | 9dpa | 60.02405624 | 57.75540816 | 58.8897322 | -0.066904121 |
| homeostatic | 9dpa | 44.84245077 | 52.15939855 | 48.50092466 | 0.217888813 |
| homeostatic | 9dpa | 31.56050297 | 38.66267148 | 35.11158723 | 0.295435439 |
| homeostatic | 9dpa | 41.00144865 | 36.12786264 | 38.56465565 | -0.187255591 |
| homeostatic | 9dpa | 98.30282876 | 109.5806045 | 103.9417166 | 0.156085786 |
| homeostatic | 9dpa | 35.51147239 | 38.13743682 | 36.8244546 | 0.090829969 |
| homeostatic | 9dpa | 63.85490602 | 68.93287181 | 66.39388891 | 0.111540662 |
| homeostatic | 9dpa | 149.2073432 | 140.1128159 | 144.6600796 | -0.090637105 |
| homeostatic | 9dpa | 62.01997862 | 69.19774347 | 65.60886104 | 0.161482747 |
| homeostatic | 9dpa | 22.72408835 | 12.52079679 | 17.62244257 | -0.859359105 |
| homeostatic | 9dpa | 27.43429777 | 24.90009733 | 26.16719755 | -0.135552141 |
| homeostatic | 9dpa | 57.05559435 | 53.97630375 | 55.51594905 | -0.059470399 |
| homeostatic | 9dpa | 53.97906349 | 36.89791916 | 45.43849132 | -0.54702825 |
| homeostatic | 9dpa | 16.14134854 | 26.63053778 | 21.38594316 | 0.722495127 |
| homeostatic | 9dpa | 34.3962506 | 46.42291603 | 40.40958331 | 0.433009737 |
| homeostatic | 9dpa | 30.75576779 | 41.15175348 | 35.95376063 | 0.420837011 |
| homeostatic | 9dpa | 79.15879709 | 43.70466805 | 61.43173257 | -0.857001041 |
| homeostatic | 9dpa | 79.35133918 | 82.00372863 | 80.6775339 | 0.052455358 |
| homeostatic | 9dpa | 47.77696485 | 46.33139565 | 47.05418025 | -0.065774605 |
| homeostatic | 9dpa | 35.22304036 | 24.03974491 | 29.63139263 | -0.552074286 |
| homeostatic | 9dpa | 102.7625866 | 111.0876814 | 106.925134 | 0.109629568 |
| homeostatic | 9dpa | 82.68676651 | 67.23315777 | 74.95996214 | -0.295928281 |
| homeostatic | 9dpa | 36.44450995 | 38.72803752 | 37.58627374 | 0.091319584 |
| homeostatic | 9dpa | 52.58982073 | 71.34417313 | 61.96699693 | 0.44019414 |
| homeostatic | 9dpa | 137.3604097 | 128.4898778 | 132.9251438 | -0.093001671 |
| homeostatic | 9dpa | 20.23398732 | 23.83012513 | 22.03205622 | 0.235192569 |
| homeostatic | 9dpa | 84.84590562 | 91.28359725 | 88.06475144 | 0.102547055 |

| | | | | | |
|---|---|---|---|---|---|
| homeostatic | 9dpa | 308.9198801 | 325.9775244 | 317.4487022 | 0.080738848 |
| homeostatic | 9dpa | 216.2381877 | 200.8807586 | 208.5594732 | -0.105346528 |
| homeostatic | 9dpa | 1318.785064 | 1197.252556 | 1258.01881 | -0.1399319 |
| homeostatic | 9dpa | 125.6277099 | 137.688192 | 131.6579509 | 0.132769304 |
| homeostatic | 9dpa | 38.48412782 | 44.4484678 | 41.46629781 | 0.199559206 |
| homeostatic | 9dpa | 115.47802 | 128.1913436 | 121.8346818 | 0.146514846 |
| homeostatic | 9dpa | 16.50123432 | 24.05717838 | 20.27920635 | 0.541536695 |
| homeostatic | 9dpa | 53.18482167 | 87.80690693 | 70.4958643 | 0.723014551 |
| homeostatic | 9dpa | 61.56649532 | 57.57640998 | 59.57145265 | -0.096736214 |
| homeostatic | 9dpa | 56.67373136 | 53.45135297 | 55.06254216 | -0.085550755 |
| homeostatic | 9dpa | 68.77678548 | 51.13044909 | 59.95361728 | -0.4273393 |
| homeostatic | 9dpa | 21.54817327 | 24.39764325 | 22.97290826 | 0.181559644 |
| homeostatic | 9dpa | 26.47330485 | 32.31594947 | 29.39462716 | 0.282868746 |
| homeostatic | 9dpa | 38.52303823 | 33.4881835 | 36.00561086 | -0.19836037 |
| homeostatic | 9dpa | 20.13972383 | 12.15595978 | 16.14784181 | -0.72890934 |
| homeostatic | 9dpa | 80.78956801 | 59.62287088 | 70.20621945 | -0.438567338 |
| homeostatic | 9dpa | 147.3097443 | 133.5554031 | 140.4325737 | -0.139536074 |
| homeostatic | 9dpa | 224.6731068 | 237.2405671 | 230.956837 | 0.081082217 |
| homeostatic | 9dpa | 48.36440922 | 33.02006546 | 40.69223734 | -0.548275875 |
| homeostatic | 9dpa | 181.6841828 | 176.7773857 | 179.2307843 | -0.031663268 |
| homeostatic | 9dpa | 443.1463771 | 465.8107292 | 454.4785531 | 0.071290018 |
| homeostatic | 9dpa | 35.74674692 | 37.87864419 | 36.81269556 | 0.072352216 |
| homeostatic | 9dpa | 316.5103232 | 283.6190311 | 300.0646771 | -0.159201406 |
| homeostatic | 9dpa | 67.98019577 | 45.9856013 | 56.98289854 | -0.562305528 |
| homeostatic | 9dpa | 482.5123167 | 496.9701299 | 489.7412233 | 0.041557401 |
| homeostatic | 9dpa | 49.71773937 | 37.31682009 | 43.51727973 | -0.414005854 |
| homeostatic | 9dpa | 188.1622984 | 168.841555 | 178.5019267 | -0.156867954 |
| homeostatic | 9dpa | 79.68466305 | 83.14202382 | 81.41334343 | 0.068079182 |
| homeostatic | 9dpa | 32.31920991 | 28.98743017 | 30.65332004 | -0.145430633 |
| homeostatic | 9dpa | 75.76459404 | 61.84182418 | 68.80320911 | -0.2905201 |
| homeostatic | 9dpa | 25.35636628 | 19.63763077 | 22.49699852 | -0.367808861 |
| homeostatic | 9dpa | 436.0894128 | 397.3577064 | 416.7235596 | -0.133686663 |
| homeostatic | 9dpa | 47.47561525 | 29.21915352 | 38.34738439 | -0.69828677 |
| homeostatic | 9dpa | 192.9008654 | 156.8678828 | 174.8843741 | -0.297378029 |
| homeostatic | 9dpa | 16.95344845 | 9.350129126 | 13.15178879 | -0.853440654 |
| homeostatic | 9dpa | 19.65126498 | 13.36740275 | 16.50933386 | -0.558985442 |
| homeostatic | 9dpa | 8.79446782 | 15.90934896 | 12.35190839 | 0.853636035 |
| homeostatic | 9dpa | 271.4188891 | 312.266385 | 291.842637 | 0.202118176 |
| homeostatic | 9dpa | 2005.630004 | 2057.998505 | 2031.814255 | 0.036698335 |
| homeostatic | 9dpa | 11165.26132 | 11377.88246 | 11271.57189 | 0.027223768 |
| homeostatic | 9dpa | 67.03556504 | 68.93542806 | 67.98549655 | 0.047879271 |
| homeostatic | 9dpa | 32.66872872 | 48.08061125 | 40.37466998 | 0.557620049 |
| homeostatic | 9dpa | 27.24716772 | 16.72337846 | 21.98527309 | -0.703544783 |
| homeostatic | 9dpa | 30.14394609 | 44.32279594 | 37.23337102 | 0.556805922 |
| homeostatic | 9dpa | 66.99149892 | 75.5662716 | 71.27888526 | 0.173143051 |

| | | | | | |
| --- | --- | --- | --- | --- | --- |
| homeostatic | 9dpa | 80.72992326 | 74.66500747 | 77.69746537 | -0.110065739 |
| homeostatic | 9dpa | 13.31204769 | 23.990433 | 18.65124035 | 0.851447154 |
| homeostatic | 9dpa | 36.35226568 | 59.28741819 | 47.81984194 | 0.706593932 |
| homeostatic | 9dpa | 18.26543316 | 32.98071998 | 25.62307657 | 0.85059486 |
| homeostatic | 9dpa | 42.98785106 | 45.8621873 | 44.42501918 | 0.091354643 |
| homeostatic | 9dpa | 23.614923 | 29.33182111 | 26.47337205 | 0.309159699 |
| homeostatic | 9dpa | 70.81459109 | 86.89869021 | 78.85664065 | 0.295600642 |
| homeostatic | 9dpa | 33.74876296 | 20.81582728 | 27.28229512 | -0.695732008 |
| homeostatic | 9dpa | 168.1321275 | 162.146506 | 165.1393168 | -0.057323614 |
| homeostatic | 9dpa | 16.94465467 | 30.55982081 | 23.75223774 | 0.850143568 |
| homeostatic | 9dpa | 112.0952243 | 117.6029969 | 114.8491106 | 0.065608827 |
| homeostatic | 9dpa | 171.2072841 | 166.0801461 | 168.6437151 | -0.037915067 |
| homeostatic | 9dpa | 23.15095151 | 17.23915716 | 20.19505434 | -0.422918943 |
| homeostatic | 9dpa | 73.31285578 | 70.3429868 | 71.82792129 | -0.067389944 |
| homeostatic | 9dpa | 341.6452907 | 349.6780156 | 345.6616531 | 0.031993394 |
| homeostatic | 9dpa | 143.8261397 | 140.6310932 | 142.2286165 | -0.043671529 |
| homeostatic | 9dpa | 54.94744321 | 59.91444696 | 57.43094509 | 0.130308506 |
| homeostatic | 9dpa | 47.05165881 | 58.68659298 | 52.8691259 | 0.321253233 |
| homeostatic | 9dpa | 137.2101284 | 102.6616877 | 119.9359081 | -0.417552403 |
| homeostatic | 9dpa | 320.086422 | 311.9341455 | 316.0102837 | -0.034839095 |
| homeostatic | 9dpa | 25.83606132 | 14.36311578 | 20.09958855 | -0.849234143 |
| homeostatic | 9dpa | 14.28171318 | 8.515296168 | 11.39850467 | -0.740154751 |
| homeostatic | 9dpa | 94.87818261 | 101.7756741 | 98.32692836 | 0.097653778 |
| homeostatic | 9dpa | 32.77094734 | 30.39055372 | 31.58075053 | -0.10326547 |
| homeostatic | 9dpa | 140.8731806 | 146.4726367 | 143.6729086 | 0.05761765 |
| homeostatic | 9dpa | 36.62538803 | 33.23213542 | 34.92876172 | -0.145299195 |
| homeostatic | 9dpa | 123.3608904 | 127.0042765 | 125.1825835 | 0.043441608 |
| homeostatic | 9dpa | 36.41422718 | 41.06853046 | 38.74137882 | 0.174417751 |
| homeostatic | 9dpa | 885.2281035 | 929.454822 | 907.3414628 | 0.071604342 |
| homeostatic | 9dpa | 93.77680616 | 76.71419167 | 85.24549891 | -0.287602943 |
| homeostatic | 9dpa | 41.72418445 | 36.26785775 | 38.9960211 | -0.199900127 |
| homeostatic | 9dpa | 87.27907606 | 102.8569518 | 95.06801392 | 0.236475444 |
| homeostatic | 9dpa | 433.350445 | 443.0178301 | 438.1841375 | 0.031808692 |
| homeostatic | 9dpa | 213.8288794 | 227.3809072 | 220.6048933 | 0.08557933 |
| homeostatic | 9dpa | 651.1334578 | 609.7882979 | 630.4608779 | -0.0934507 |
| homeostatic | 9dpa | 175.5498726 | 107.9174194 | 141.733646 | -0.702033991 |
| homeostatic | 9dpa | 16.4146086 | 26.8421958 | 21.6284022 | 0.710565888 |
| homeostatic | 9dpa | 25557.80567 | 26253.82466 | 25905.81517 | 0.038801753 |
| homeostatic | 9dpa | 3617.677277 | 3717.17377 | 3667.425524 | 0.039007728 |
| homeostatic | 9dpa | 18.90069859 | 27.85907472 | 23.37988665 | 0.560693026 |
| homeostatic | 9dpa | 69.61091606 | 38.7175793 | 54.16424768 | -0.845691164 |
| homeostatic | 9dpa | 30.70048011 | 37.65230459 | 34.17639235 | 0.290672692 |
| homeostatic | 9dpa | 30.70048011 | 37.65230459 | 34.17639235 | 0.290672692 |
| homeostatic | 9dpa | 30.70048011 | 37.65230459 | 34.17639235 | 0.290672692 |
| homeostatic | 9dpa | 35.33704948 | 19.63815471 | 27.4876021 | -0.84607073 |

| | | | | | |
|---|---|---|---|---|---|
| homeostatic | 9dpa | 41.89626593 | 55.6454347 | 48.77085031 | 0.410103119 |
| homeostatic | 9dpa | 64.9875311 | 60.76822894 | 62.87788002 | -0.091157947 |
| homeostatic | 9dpa | 314.574758 | 292.7140307 | 303.6443944 | -0.103729463 |
| homeostatic | 9dpa | 29.65062402 | 43.64959419 | 36.65010911 | 0.556801769 |
| homeostatic | 9dpa | 143.5237921 | 149.1207344 | 146.3222633 | 0.058236266 |
| homeostatic | 9dpa | 482.8801162 | 528.3181325 | 505.5991244 | 0.128967186 |
| homeostatic | 9dpa | 83.30144799 | 79.91084235 | 81.60614517 | -0.064556321 |
| homeostatic | 9dpa | 40.71368154 | 35.85205598 | 38.28286876 | -0.178800426 |
| homeostatic | 9dpa | 65.06161674 | 40.15408593 | 52.60785134 | -0.695778669 |
| homeostatic | 9dpa | 115.813294 | 121.3373298 | 118.5753119 | 0.071740817 |
| homeostatic | 9dpa | 37.00242278 | 66.40152049 | 51.70197163 | 0.844001663 |
| homeostatic | 9dpa | 1247.146105 | 1302.985637 | 1275.065871 | 0.063467153 |
| homeostatic | 9dpa | 99.08756656 | 106.932272 | 103.0099193 | 0.11118427 |
| homeostatic | 9dpa | 36.07492251 | 41.08664857 | 38.58078554 | 0.189691337 |
| homeostatic | 9dpa | 141.2614178 | 137.1961153 | 139.2287666 | -0.0500567 |
| homeostatic | 9dpa | 10.37296204 | 18.63988983 | 14.50642594 | 0.845458951 |
| homeostatic | 9dpa | 59.91421169 | 57.18128581 | 58.54774875 | -0.070708188 |
| homeostatic | 9dpa | 359.3178298 | 346.9551786 | 353.1365042 | -0.049497499 |
| homeostatic | 9dpa | 108.3584161 | 114.2266893 | 111.2925527 | 0.080490722 |
| homeostatic | 9dpa | 152.710737 | 144.5259171 | 148.618327 | -0.07567514 |
| homeostatic | 9dpa | 41.16657412 | 34.00664973 | 37.58661192 | -0.279392292 |
| homeostatic | 9dpa | 57.74806251 | 60.01139876 | 58.87973063 | 0.046671866 |
| homeostatic | 9dpa | 91.63499404 | 113.7340712 | 102.6845326 | 0.311320142 |
| homeostatic | 9dpa | 20.08244821 | 29.29666772 | 24.68955796 | 0.545406226 |
| homeostatic | 9dpa | 56.51717603 | 53.14513319 | 54.83115461 | -0.085681059 |
| homeostatic | 9dpa | 17.12389302 | 9.517095717 | 13.32049437 | -0.843497564 |
| homeostatic | 9dpa | 109.9407775 | 94.28616093 | 102.1134692 | -0.219624407 |
| homeostatic | 9dpa | 36.94118974 | 45.88020146 | 41.4106956 | 0.311007286 |
| homeostatic | 9dpa | 5587.421305 | 5669.585103 | 5628.503204 | 0.021243697 |
| homeostatic | 9dpa | 78.70410516 | 76.39329598 | 77.54870057 | -0.045314701 |
| homeostatic | 9dpa | 54.6843032 | 37.46853091 | 46.07641706 | -0.545612967 |
| homeostatic | 9dpa | 37.39098551 | 28.18438243 | 32.78768397 | -0.409309604 |
| homeostatic | 9dpa | 38.02638929 | 32.28007833 | 35.15323381 | -0.226269379 |
| homeostatic | 9dpa | 34.88007748 | 25.5331846 | 30.20663104 | -0.450896382 |
| homeostatic | 9dpa | 66.8282803 | 50.1197211 | 58.4740007 | -0.414631541 |
| homeostatic | 9dpa | 278.0692385 | 282.5838241 | 280.3265313 | 0.027447739 |
| homeostatic | 9dpa | 31.79161923 | 36.18513802 | 33.98837863 | 0.186068279 |
| homeostatic | 9dpa | 125.911436 | 103.7177315 | 114.8145837 | -0.278088774 |
| homeostatic | 9dpa | 327.9145099 | 311.9140277 | 319.9142688 | -0.069934307 |
| homeostatic | 9dpa | 379.1290169 | 402.9998077 | 391.0644123 | 0.089113379 |
| homeostatic | 9dpa | 46.73631028 | 45.42949948 | 46.08290488 | -0.054848997 |
| homeostatic | 9dpa | 52.29226029 | 59.13620394 | 55.71423212 | 0.177960917 |
| homeostatic | 9dpa | 48.13097099 | 86.0521163 | 67.09154364 | 0.838588258 |
| homeostatic | 9dpa | 86.91784029 | 53.56403954 | 70.24093991 | -0.698864782 |
| homeostatic | 9dpa | 113.0293024 | 77.23993121 | 95.13461682 | -0.548314862 |

| | | | | | |
|---|---|---|---|---|---|
| homeostatic | 9dpa | 87.27357687 | 117.4641202 | 102.3688485 | 0.428908951 |
| homeostatic | 9dpa | 93.96524712 | 96.53057281 | 95.24790997 | 0.042566133 |
| homeostatic | 9dpa | 15385.86268 | 15662.51031 | 15524.18649 | 0.025689384 |
| homeostatic | 9dpa | 39.83233789 | 29.72226667 | 34.77730228 | -0.423691866 |
| homeostatic | 9dpa | 21.74238756 | 31.58514741 | 26.66376748 | 0.53978812 |
| homeostatic | 9dpa | 16.77940405 | 10.18496208 | 13.48218307 | -0.715113319 |
| homeostatic | 9dpa | 79.66391798 | 59.7237096 | 69.69381379 | -0.415252009 |
| homeostatic | 9dpa | 22.06087934 | 32.47174097 | 27.26631016 | 0.557485624 |
| homeostatic | 9dpa | 165.2264723 | 236.3468275 | 200.7866499 | 0.51653407 |
| homeostatic | 9dpa | 44.36559827 | 72.01920411 | 58.19240119 | 0.698004096 |
| homeostatic | 9dpa | 64.8354253 | 36.29468944 | 50.56505737 | -0.837474597 |
| homeostatic | 9dpa | 22.32791281 | 32.77732177 | 27.55261729 | 0.552693512 |
| homeostatic | 9dpa | 22.38129813 | 27.89530795 | 25.13830304 | 0.321809324 |
| homeostatic | 9dpa | 37.21495823 | 34.45467111 | 35.83481467 | -0.106506102 |
| homeostatic | 9dpa | 29.70265528 | 36.45890448 | 33.08077988 | 0.298692974 |
| homeostatic | 9dpa | 82.95575024 | 81.04714246 | 82.00144635 | -0.042417105 |
| homeostatic | 9dpa | 67.22626664 | 61.81843028 | 64.52234846 | -0.119153912 |
| homeostatic | 9dpa | 110.6473873 | 132.7121065 | 121.6797469 | 0.26113359 |
| homeostatic | 9dpa | 35.98841719 | 33.62124308 | 34.80483013 | -0.09386949 |
| homeostatic | 9dpa | 43.38175329 | 63.23005676 | 53.30590502 | 0.543933879 |
| homeostatic | 9dpa | 58.19063891 | 47.84215821 | 53.01639856 | -0.280407945 |
| homeostatic | 9dpa | 67.50128434 | 37.79863182 | 52.64995808 | -0.836382659 |
| homeostatic | 9dpa | 26.946278 | 38.93400594 | 32.94014197 | 0.53189218 |
| homeostatic | 9dpa | 265.8535379 | 259.8952929 | 262.8744154 | -0.030405785 |
| homeostatic | 9dpa | 37.89843738 | 42.32526147 | 40.11184942 | 0.16416878 |
| homeostatic | 9dpa | 234.1532564 | 247.4273589 | 240.7903077 | 0.078052499 |
| homeostatic | 9dpa | 43.26775304 | 29.85080121 | 36.55927713 | -0.535964031 |
| homeostatic | 9dpa | 98.90707939 | 92.06774083 | 95.48741011 | -0.104009807 |
| homeostatic | 9dpa | 407.3020431 | 412.6757911 | 409.9889171 | 0.023703842 |
| homeostatic | 9dpa | 102.1395517 | 96.47198175 | 99.3057667 | -0.081111935 |
| homeostatic | 9dpa | 38.3096689 | 55.72727921 | 47.01847406 | 0.540903646 |
| homeostatic | 9dpa | 785.8710422 | 767.4103105 | 776.6406764 | -0.034848597 |
| homeostatic | 9dpa | 364.6178835 | 354.1971924 | 359.407538 | -0.040836338 |
| homeostatic | 9dpa | 38.18973071 | 55.79283131 | 46.99128101 | 0.54620298 |
| homeostatic | 9dpa | 32.72545058 | 18.34502226 | 25.53523642 | -0.835465175 |
| homeostatic | 9dpa | 35.39446959 | 36.92286303 | 36.15866631 | 0.076137805 |
| homeostatic | 9dpa | 56.10701952 | 41.65201104 | 48.87951528 | -0.427172303 |
| homeostatic | 9dpa | 40.96534188 | 32.02133454 | 36.49333821 | -0.360449519 |
| homeostatic | 9dpa | 19.46995337 | 28.73692525 | 24.10343931 | 0.560210181 |
| homeostatic | 9dpa | 424.3976727 | 446.8515367 | 435.6246047 | 0.072103092 |
| homeostatic | 9dpa | 1255.672796 | 847.6275043 | 1051.65015 | -0.567296432 |
| homeostatic | 9dpa | 60.78092801 | 55.70467628 | 58.24280214 | -0.122860204 |
| homeostatic | 9dpa | 36.02133745 | 22.28851242 | 29.15492493 | -0.692663777 |
| homeostatic | 9dpa | 538.0942924 | 574.6177212 | 556.3560068 | 0.093458918 |
| homeostatic | 9dpa | 151.4158203 | 157.043913 | 154.2298667 | 0.049439328 |

| | | | | | |
|---|---|---|---|---|---|
| homeostatic | 9dpa | 11.68497562 | 20.81856271 | 16.25176916 | 0.834375045 |
| homeostatic | 9dpa | 191.3228831 | 179.2868285 | 185.3048558 | -0.091049922 |
| homeostatic | 9dpa | 67.60295498 | 46.44285334 | 57.02290416 | -0.542199519 |
| homeostatic | 9dpa | 16.37479844 | 26.43545744 | 21.40512794 | 0.691996264 |
| homeostatic | 9dpa | 265.8116086 | 247.5901856 | 256.7008971 | -0.101468345 |
| homeostatic | 9dpa | 22.93650194 | 14.14860901 | 18.54255547 | -0.698579378 |
| homeostatic | 9dpa | 23.66025298 | 26.50015031 | 25.08020164 | 0.172667845 |
| homeostatic | 9dpa | 493.764415 | 506.8208631 | 500.2926391 | 0.038960254 |
| homeostatic | 9dpa | 106.2251044 | 100.571993 | 103.3985487 | -0.072898279 |
| homeostatic | 9dpa | 24.82862807 | 30.30029995 | 27.56446401 | 0.28816929 |
| homeostatic | 9dpa | 47.56481766 | 43.6595651 | 45.61219138 | -0.128149745 |
| homeostatic | 9dpa | 23.22641501 | 41.37044997 | 32.29843249 | 0.831494884 |
| homeostatic | 9dpa | 53.24301169 | 77.87502589 | 65.55901879 | 0.548113445 |
| homeostatic | 9dpa | 14.69057443 | 19.79373334 | 17.24215389 | 0.428078019 |
| homeostatic | 9dpa | 190.1816789 | 216.4958374 | 203.3387582 | 0.187717239 |
| homeostatic | 9dpa | 25.136754 | 28.54570054 | 26.84122727 | 0.182924719 |
| homeostatic | 9dpa | 39.99830799 | 48.64439963 | 44.32135381 | 0.28445639 |
| homeostatic | 9dpa | 96.86969143 | 104.1603129 | 100.5150022 | 0.104613851 |
| homeostatic | 9dpa | 41.38909675 | 36.47438489 | 38.93174082 | -0.174919251 |
| homeostatic | 9dpa | 21.2738647 | 23.83658115 | 22.55522292 | 0.152876267 |
| homeostatic | 9dpa | 38.48843588 | 36.30694966 | 37.39769277 | -0.082763081 |
| homeostatic | 9dpa | 164.5504956 | 168.9598957 | 166.7551956 | 0.037733234 |
| homeostatic | 9dpa | 65.53504205 | 40.35563372 | 52.94533788 | -0.699956588 |
| homeostatic | 9dpa | 136.9957509 | 131.798975 | 134.397363 | -0.050089468 |
| homeostatic | 9dpa | 135.2950161 | 127.9065033 | 131.6007597 | -0.081948812 |
| homeostatic | 9dpa | 504.3355742 | 520.8625679 | 512.5990711 | 0.046295873 |
| homeostatic | 9dpa | 1784.45781 | 1733.773104 | 1759.115457 | -0.040583583 |
| homeostatic | 9dpa | 49.99841948 | 72.57533677 | 61.28687813 | 0.536845375 |
| homeostatic | 9dpa | 51.18519339 | 31.94823458 | 41.56671398 | -0.680114525 |
| homeostatic | 9dpa | 24.33659202 | 17.98635397 | 21.16147299 | -0.432325618 |
| homeostatic | 9dpa | 45.00675436 | 53.36608903 | 49.18642169 | 0.247424264 |
| homeostatic | 9dpa | 276.287434 | 285.7713262 | 281.0293801 | 0.046369643 |
| homeostatic | 9dpa | 58.74589635 | 78.05464631 | 68.40027133 | 0.41020651 |
| homeostatic | 9dpa | 378.2310282 | 372.2544445 | 375.2427363 | -0.019919146 |
| homeostatic | 9dpa | 256.7712465 | 248.2058099 | 252.4885282 | -0.050395007 |
| homeostatic | 9dpa | 120.2498297 | 125.2036808 | 122.7267553 | 0.063848101 |
| homeostatic | 9dpa | 28.30173892 | 22.5350235 | 25.41838121 | -0.333297644 |
| homeostatic | 9dpa | 28.83538609 | 33.04479506 | 30.94009057 | 0.193006262 |
| homeostatic | 9dpa | 27.00791388 | 31.51364137 | 29.26077763 | 0.222030465 |
| homeostatic | 9dpa | 104.9607254 | 93.83683572 | 99.39878055 | -0.163042028 |
| homeostatic | 9dpa | 34.25542099 | 31.67254391 | 32.96398245 | -0.103055094 |
| homeostatic | 9dpa | 191.6994916 | 205.4964785 | 198.5979851 | 0.099398483 |
| homeostatic | 9dpa | 869.1545433 | 851.8476421 | 860.5010927 | -0.027895585 |
| homeostatic | 9dpa | 924.6986359 | 698.1728128 | 811.4357244 | -0.405481061 |
| homeostatic | 9dpa | 152.7010501 | 162.0648746 | 157.3829624 | 0.082171805 |

| | | | | | |
|---|---|---|---|---|---|
| homeostatic | 9dpa | 107.3612885 | 104.0545709 | 105.7079297 | -0.054786108 |
| homeostatic | 9dpa | 31.95941061 | 18.03029428 | 24.99485244 | -0.828005742 |
| homeostatic | 9dpa | 364.066227 | 378.7887482 | 371.4274876 | 0.058225933 |
| homeostatic | 9dpa | 141.2703718 | 104.4038606 | 122.8371162 | -0.435880239 |
| homeostatic | 9dpa | 63.12027393 | 58.45739841 | 60.78883617 | -0.104773388 |
| homeostatic | 9dpa | 50.67758399 | 61.77716027 | 56.22737213 | 0.286098265 |
| homeostatic | 9dpa | 91.33085059 | 93.68614079 | 92.50849569 | 0.042810172 |
| homeostatic | 9dpa | 73.27971147 | 71.19096261 | 72.23533704 | -0.042530106 |
| homeostatic | 9dpa | 55.75200449 | 51.85502123 | 53.80351286 | -0.1156537 |
| homeostatic | 9dpa | 54.162223 | 49.22192426 | 51.69207363 | -0.128430265 |
| homeostatic | 9dpa | 31.5199273 | 25.34378126 | 28.43185428 | -0.309410127 |
| homeostatic | 9dpa | 35.051937 | 42.44713113 | 38.74953407 | 0.276084867 |
| homeostatic | 9dpa | 138.9415732 | 103.5585669 | 121.2500701 | -0.423811962 |
| homeostatic | 9dpa | 90.86363782 | 80.27123582 | 85.56743682 | -0.178235952 |
| homeostatic | 9dpa | 90.86363782 | 80.27123582 | 85.56743682 | -0.178235952 |
| homeostatic | 9dpa | 41.73562708 | 33.83144876 | 37.78353792 | -0.303551981 |
| homeostatic | 9dpa | 1110.964345 | 1088.605345 | 1099.784845 | -0.028609697 |
| homeostatic | 9dpa | 259.594081 | 247.4391929 | 253.5166369 | -0.06456388 |
| homeostatic | 9dpa | 101.1832167 | 108.09854 | 104.6408784 | 0.090701067 |
| homeostatic | 9dpa | 514.9717029 | 498.7497499 | 506.8607264 | -0.049422202 |
| homeostatic | 9dpa | 57.75154281 | 60.80184812 | 59.27669547 | 0.07812201 |
| homeostatic | 9dpa | 78.19189786 | 69.86576939 | 74.02883363 | -0.160743654 |
| homeostatic | 9dpa | 144.4511383 | 179.7289325 | 162.0900354 | 0.315127624 |
| homeostatic | 9dpa | 31.23598672 | 27.09491531 | 29.16545101 | -0.201310794 |
| homeostatic | 9dpa | 72.60215029 | 70.08675649 | 71.34445339 | -0.053698902 |
| homeostatic | 9dpa | 40.80044314 | 30.52077756 | 35.66061035 | -0.422388126 |
| homeostatic | 9dpa | 59.75728134 | 33.76645334 | 46.76186734 | -0.824615283 |
| homeostatic | 9dpa | 17.1781967 | 24.99800706 | 21.08810188 | 0.540606352 |
| homeostatic | 9dpa | 77.92060409 | 75.88721273 | 76.90390841 | -0.048585509 |
| homeostatic | 9dpa | 52.5999093 | 46.96755476 | 49.78373203 | -0.158764698 |
| homeostatic | 9dpa | 45.25358791 | 60.00891934 | 52.63125362 | 0.407342386 |
| homeostatic | 9dpa | 22.4527221 | 25.96147047 | 24.20709629 | 0.20554715 |
| homeostatic | 9dpa | 39.64439794 | 36.33694574 | 37.99067184 | -0.12899823 |
| homeostatic | 9dpa | 218.6762706 | 222.6109267 | 220.6435986 | 0.023754494 |
| homeostatic | 9dpa | 76.7492577 | 71.43380435 | 74.09153102 | -0.108732994 |
| homeostatic | 9dpa | 870.1633076 | 842.2553042 | 856.2093059 | -0.047691046 |
| homeostatic | 9dpa | 1944.718318 | 1891.635635 | 1918.176976 | -0.038969336 |
| homeostatic | 9dpa | 17.49565215 | 9.8510289 | 13.67334052 | -0.824091942 |
| homeostatic | 9dpa | 17.49565215 | 9.8510289 | 13.67334052 | -0.824091942 |
| homeostatic | 9dpa | 24.48280605 | 43.2622996 | 33.87255282 | 0.822062772 |
| homeostatic | 9dpa | 123.7791684 | 121.4030257 | 122.5910971 | -0.037182198 |
| homeostatic | 9dpa | 97.51837784 | 104.9872725 | 101.2528251 | 0.101287696 |
| homeostatic | 9dpa | 46.01513239 | 40.01842379 | 43.01677809 | -0.206413066 |
| homeostatic | 9dpa | 29.87068603 | 16.86362574 | 23.36715589 | -0.822148023 |
| homeostatic | 9dpa | 13.07895214 | 23.14937673 | 18.11416444 | 0.822657443 |

| | | | | | |
|---|---|---|---|---|---|
| homeostatic | 9dpa | 1293.81294 | 1267.760117 | 1280.786528 | -0.028547057 |
| homeostatic | 9dpa | 41.7123393 | 48.14951242 | 44.93092586 | 0.211004903 |
| homeostatic | 9dpa | 27.24568279 | 31.69057588 | 29.46812934 | 0.220994988 |
| homeostatic | 9dpa | 58.12015496 | 61.9744003 | 60.04727763 | 0.094700142 |
| homeostatic | 9dpa | 44.84989589 | 37.27146409 | 41.06067999 | -0.262608038 |
| homeostatic | 9dpa | 18.08389083 | 31.91380362 | 24.99884723 | 0.820757693 |
| homeostatic | 9dpa | 93.14733956 | 89.59235028 | 91.36984492 | -0.061638027 |
| homeostatic | 9dpa | 200.6199416 | 203.6845237 | 202.1522327 | 0.026324567 |
| homeostatic | 9dpa | 127.2300375 | 94.48284744 | 110.8564425 | -0.429409922 |
| homeostatic | 9dpa | 53.33322346 | 36.84014229 | 45.08668287 | -0.532092645 |
| homeostatic | 9dpa | 995.7593865 | 981.5007896 | 988.630088 | -0.020855584 |
| homeostatic | 9dpa | 53.20200767 | 58.04635614 | 55.62418191 | 0.130868768 |
| homeostatic | 9dpa | 24.47433088 | 35.34897905 | 29.91165496 | 0.530800935 |
| homeostatic | 9dpa | 48.87578876 | 43.60506931 | 46.24042904 | -0.163383053 |
| homeostatic | 9dpa | 23.15679219 | 37.30808407 | 30.23243813 | 0.688030087 |
| homeostatic | 9dpa | 313.0001906 | 300.6874157 | 306.8438032 | -0.057015896 |
| homeostatic | 9dpa | 24.50614215 | 13.8582271 | 19.18218462 | -0.819081725 |
| homeostatic | 9dpa | 30.30584138 | 18.69783303 | 24.50183721 | -0.699753279 |
| homeostatic | 9dpa | 137.0106412 | 133.5710027 | 135.2908219 | -0.039813247 |
| homeostatic | 9dpa | 347.7908464 | 358.911502 | 353.3511742 | 0.042701238 |
| homeostatic | 9dpa | 22.62234399 | 26.28522428 | 24.45378413 | 0.212816995 |
| homeostatic | 9dpa | 277.1517014 | 304.219028 | 290.6853647 | 0.134592455 |
| homeostatic | 9dpa | 691.5505252 | 719.1026732 | 705.3265992 | 0.058208913 |
| homeostatic | 9dpa | 28.78201414 | 30.17621217 | 29.47911316 | 0.075069985 |
| homeostatic | 9dpa | 32.79405173 | 18.64149069 | 25.71777121 | -0.817024525 |
| homeostatic | 9dpa | 23.9087959 | 31.29543613 | 27.60211602 | 0.388699465 |
| homeostatic | 9dpa | 41.56098896 | 34.2043058 | 37.88264738 | -0.281693941 |
| homeostatic | 9dpa | 43.10026046 | 29.68401314 | 36.3921368 | -0.536790071 |
| homeostatic | 9dpa | 93.86370716 | 81.81631116 | 87.84000916 | -0.194412573 |
| homeostatic | 9dpa | 77.18206928 | 73.77442855 | 75.47824892 | -0.061802524 |
| homeostatic | 9dpa | 97.18331664 | 94.05621288 | 95.61976476 | -0.045244594 |
| homeostatic | 9dpa | 71.6699735 | 67.88573232 | 69.77785291 | -0.089946595 |
| homeostatic | 9dpa | 106.4532943 | 167.3015078 | 136.8774011 | 0.652221167 |
| homeostatic | 9dpa | 37.10890147 | 41.24853918 | 39.17872032 | 0.155715733 |
| homeostatic | 9dpa | 30.57180243 | 27.84574883 | 29.20877563 | -0.142881248 |
| homeostatic | 9dpa | 84.59859171 | 123.251738 | 103.9251649 | 0.543429817 |
| homeostatic | 9dpa | 75.46331975 | 92.33008043 | 83.89670009 | 0.289342668 |
| homeostatic | 9dpa | 29.83859971 | 27.58707205 | 28.71283588 | -0.103133559 |
| homeostatic | 9dpa | 370.31139 | 365.0800937 | 367.6957418 | -0.018402711 |
| homeostatic | 9dpa | 88.80302602 | 92.17588112 | 90.48945357 | 0.055797089 |
| homeostatic | 9dpa | 11.71425772 | 19.0900871 | 15.40217241 | 0.703880307 |
| homeostatic | 9dpa | 21.80001176 | 12.35552777 | 17.07776977 | -0.815531946 |
| homeostatic | 9dpa | 88.31544581 | 61.31181524 | 74.81363052 | -0.525500574 |
| homeostatic | 9dpa | 207.0107649 | 212.0306962 | 209.5207305 | 0.034230926 |
| homeostatic | 9dpa | 203.0594963 | 223.5972475 | 213.3283719 | 0.136647524 |

| | | | | | |
|---|---|---|---|---|---|
| homeostatic | 9dpa | 123.673239 | 85.23681465 | 104.4550268 | -0.536825764 |
| homeostatic | 9dpa | 15.56150055 | 8.862348034 | 12.21192429 | -0.815770992 |
| homeostatic | 9dpa | 28.86002205 | 27.19955801 | 28.02979003 | -0.089149647 |
| homeostatic | 9dpa | 202.0937993 | 192.6954998 | 197.3946495 | -0.06459537 |
| homeostatic | 9dpa | 59.14082486 | 44.8667191 | 52.00377198 | -0.398579208 |
| homeostatic | 9dpa | 8.054768632 | 14.15906393 | 11.10691628 | 0.815791557 |
| homeostatic | 9dpa | 2047.720964 | 2130.656422 | 2089.188693 | 0.057321441 |
| homeostatic | 9dpa | 41.25306985 | 38.66853466 | 39.96080225 | -0.081864156 |
| homeostatic | 9dpa | 27.85422005 | 41.21067175 | 34.5324459 | 0.563868864 |
| homeostatic | 9dpa | 23.29608346 | 40.89451334 | 32.0952984 | 0.812741476 |
| homeostatic | 9dpa | 78.89616783 | 76.08223323 | 77.48920053 | -0.04293212 |
| homeostatic | 9dpa | 386.9401534 | 361.9689363 | 374.4545448 | -0.097175061 |
| homeostatic | 9dpa | 987.4548792 | 973.0509682 | 980.2529237 | -0.017586977 |
| homeostatic | 9dpa | 28.70949214 | 26.01076695 | 27.36012954 | -0.154372521 |
| homeostatic | 9dpa | 35.24959962 | 20.03599098 | 27.6427953 | -0.812635196 |
| homeostatic | 9dpa | 59.1407031 | 57.16811989 | 58.1544115 | -0.050742877 |
| homeostatic | 9dpa | 115.8493962 | 120.5562134 | 118.2028048 | 0.059832014 |
| homeostatic | 9dpa | 21005.33653 | 21491.00992 | 21248.17323 | 0.032988714 |
| homeostatic | 9dpa | 25.78158537 | 19.43892056 | 22.61025296 | -0.411871859 |
| homeostatic | 9dpa | 114.2557863 | 103.5460069 | 108.9008966 | -0.14030271 |
| homeostatic | 9dpa | 45.04727881 | 42.00736602 | 43.52732242 | -0.101352091 |
| homeostatic | 9dpa | 37.48207376 | 35.19069683 | 36.3363853 | -0.109026741 |
| homeostatic | 9dpa | 11.72595709 | 20.62472308 | 16.17534009 | 0.813479644 |
| homeostatic | 9dpa | 126.9751121 | 131.4391282 | 129.2071202 | 0.045930314 |
| homeostatic | 9dpa | 137.2458186 | 154.047178 | 145.6464983 | 0.164220001 |
| homeostatic | 9dpa | 71.63668872 | 86.7493895 | 79.19303911 | 0.276041697 |
| homeostatic | 9dpa | 35.21951561 | 32.33236035 | 33.77593798 | -0.114248335 |
| homeostatic | 9dpa | 1287.416 | 1310.862182 | 1299.139091 | 0.026565931 |
| homeostatic | 9dpa | 1159.090415 | 1185.745195 | 1172.417805 | 0.033796628 |
| homeostatic | 9dpa | 92.13310749 | 111.298807 | 101.7159572 | 0.271925828 |
| homeostatic | 9dpa | 21.10058588 | 16.02264673 | 18.56161631 | -0.400433646 |
| homeostatic | 9dpa | 138.9939305 | 133.8297748 | 136.4118527 | -0.04999301 |
| homeostatic | 9dpa | 30.53227793 | 17.36452552 | 23.94840173 | -0.811461849 |
| homeostatic | 9dpa | 21.69447484 | 34.63187308 | 28.16317396 | 0.67508239 |
| homeostatic | 9dpa | 112.1911065 | 100.6423917 | 106.4167491 | -0.157918 |
| homeostatic | 9dpa | 31.11915588 | 41.81678512 | 36.4679705 | 0.424537092 |
| homeostatic | 9dpa | 141.4792805 | 146.5047651 | 143.9920228 | 0.055606786 |
| homeostatic | 9dpa | 74.87809987 | 93.10882704 | 83.99346346 | 0.313377248 |
| homeostatic | 9dpa | 158.594245 | 150.0629648 | 154.3286049 | -0.084135149 |
| homeostatic | 9dpa | 98.54463625 | 103.160681 | 100.8526586 | 0.064055602 |
| homeostatic | 9dpa | 97.92332243 | 74.12865926 | 86.02599085 | -0.401532898 |
| homeostatic | 9dpa | 15.57996749 | 25.03584044 | 20.30790396 | 0.684377932 |
| homeostatic | 9dpa | 47.26860251 | 42.8203309 | 45.04446671 | -0.138483692 |
| homeostatic | 9dpa | 15.60045823 | 22.18500193 | 18.89273008 | 0.509499433 |
| homeostatic | 9dpa | 198.0915091 | 225.0985462 | 211.5950277 | 0.183046139 |

| | | | | | |
| --- | --- | --- | --- | --- | --- |
| homeostatic | 9dpa | 365.496946 | 377.8255869 | 371.6612665 | 0.049259271 |
| homeostatic | 9dpa | 25.56632359 | 27.69565751 | 26.63099055 | 0.130247405 |
| homeostatic | 9dpa | 26.17998323 | 22.34368335 | 24.26183329 | -0.222055167 |
| homeostatic | 9dpa | 115.3117828 | 110.3730947 | 112.8424388 | -0.053216331 |
| homeostatic | 9dpa | 154.0145672 | 144.7914619 | 149.4030145 | -0.087175404 |
| homeostatic | 9dpa | 5506.894591 | 5438.273424 | 5472.584008 | -0.018392692 |
| homeostatic | 9dpa | 12.55460823 | 20.30103848 | 16.42782335 | 0.69158084 |
| homeostatic | 9dpa | 53.4025502 | 44.12968554 | 48.76611787 | -0.274388033 |
| homeostatic | 9dpa | 92.00314226 | 87.4978978 | 89.75052003 | -0.072215894 |
| homeostatic | 9dpa | 491.9802001 | 478.638605 | 485.3094025 | -0.043128508 |
| homeostatic | 9dpa | 28.09890835 | 25.41645982 | 26.75768409 | -0.145929404 |
| homeostatic | 9dpa | 173.404085 | 168.8703964 | 171.1372407 | -0.033263249 |
| homeostatic | 9dpa | 19.61842821 | 34.38281627 | 27.00062224 | 0.808951867 |
| homeostatic | 9dpa | 43.95776541 | 76.95218718 | 60.4549763 | 0.807976584 |
| homeostatic | 9dpa | 157.1149459 | 196.2778442 | 176.696395 | 0.320658367 |
| homeostatic | 9dpa | 40.69168607 | 23.20835622 | 31.95002115 | -0.808192446 |
| homeostatic | 9dpa | 26.43030199 | 15.09885814 | 20.76458006 | -0.808741896 |
| homeostatic | 9dpa | 55.72988587 | 42.18386694 | 48.95687641 | -0.399286631 |
| homeostatic | 9dpa | 53.2253552 | 49.8072633 | 51.51630925 | -0.097843365 |
| homeostatic | 9dpa | 155.1211478 | 135.4879837 | 145.3045657 | -0.195910025 |
| homeostatic | 9dpa | 34.9523721 | 19.96501855 | 27.45869533 | -0.807608851 |
| homeostatic | 9dpa | 40.07721358 | 57.78675161 | 48.93198259 | 0.527721934 |
| homeostatic | 9dpa | 81.73763968 | 74.12310544 | 77.93037256 | -0.137413095 |
| homeostatic | 9dpa | 99.04085867 | 119.0096438 | 109.0252512 | 0.264438539 |
| homeostatic | 9dpa | 63.05638859 | 60.58552804 | 61.82095832 | -0.059700853 |
| homeostatic | 9dpa | 56.43956727 | 63.62019218 | 60.02987973 | 0.173739211 |
| homeostatic | 9dpa | 401.4793971 | 388.3506542 | 394.9150256 | -0.047836544 |
| homeostatic | 9dpa | 23.20895391 | 28.08699948 | 25.64797669 | 0.275503384 |
| homeostatic | 9dpa | 23.20895391 | 28.08699948 | 25.64797669 | 0.275503384 |
| homeostatic | 9dpa | 23.20895391 | 28.08699948 | 25.64797669 | 0.275503384 |
| homeostatic | 9dpa | 23.20895391 | 28.08699948 | 25.64797669 | 0.275503384 |
| homeostatic | 9dpa | 23.20895391 | 28.08699948 | 25.64797669 | 0.275503384 |
| homeostatic | 9dpa | 97.01200428 | 102.4399861 | 99.72599521 | 0.076876475 |
| homeostatic | 9dpa | 723.0790622 | 742.216711 | 732.6478866 | 0.040183306 |
| homeostatic | 9dpa | 213.5456079 | 191.6987139 | 202.6221609 | -0.153442729 |
| homeostatic | 9dpa | 19.47495936 | 34.0497236 | 26.76234148 | 0.806439872 |
| homeostatic | 9dpa | 29.50367043 | 42.36745364 | 35.93556204 | 0.523536508 |
| homeostatic | 9dpa | 187.4813304 | 229.6626702 | 208.5720003 | 0.292506529 |
| homeostatic | 9dpa | 52.15681204 | 42.40560858 | 47.28121031 | -0.301781194 |
| homeostatic | 9dpa | 48.70782177 | 27.86221277 | 38.28501727 | -0.80562105 |
| homeostatic | 9dpa | 86.99712739 | 60.43044941 | 73.7137884 | -0.524789918 |
| homeostatic | 9dpa | 29.24926912 | 16.69665915 | 22.97296413 | -0.806160444 |
| homeostatic | 9dpa | 58.59918278 | 84.22703844 | 71.41311061 | 0.524075329 |
| homeostatic | 9dpa | 100.8875392 | 57.76959464 | 79.32856692 | -0.804605333 |
| homeostatic | 9dpa | 118.6850385 | 112.8486874 | 115.766863 | -0.070146804 |

| | | | | | |
|---|---|---|---|---|---|
| homeostatic | 9dpa | 325.8813196 | 307.2916662 | 316.5864929 | -0.082137486 |
| homeostatic | 9dpa | 280.3631956 | 356.8442818 | 318.6037387 | 0.348256021 |
| homeostatic | 9dpa | 423.1895871 | 417.9000402 | 420.5448137 | -0.018380277 |
| homeostatic | 9dpa | 133.9920868 | 141.7649738 | 137.8785303 | 0.076172944 |
| homeostatic | 9dpa | 79.83158002 | 77.72857479 | 78.7800774 | -0.040960156 |
| homeostatic | 9dpa | 24.00284991 | 13.75191936 | 18.87738464 | -0.805990339 |
| homeostatic | 9dpa | 96.45728835 | 99.78361206 | 98.1204502 | 0.048683389 |
| homeostatic | 9dpa | 28.27070199 | 31.43924217 | 29.85497208 | 0.144804308 |
| homeostatic | 9dpa | 107.3860969 | 101.1666652 | 104.276381 | -0.08468397 |
| homeostatic | 9dpa | 30.50637133 | 21.14851423 | 25.82744278 | -0.529046296 |
| homeostatic | 9dpa | 14.95230279 | 9.167946242 | 12.06012452 | -0.710740062 |
| homeostatic | 9dpa | 27.18046127 | 15.52789301 | 21.35417714 | -0.804821741 |
| homeostatic | 9dpa | 38.73778869 | 55.43503322 | 47.08641096 | 0.517816031 |
| homeostatic | 9dpa | 59.86069108 | 41.58401934 | 50.72235521 | -0.525428718 |
| homeostatic | 9dpa | 66.82139075 | 55.33341696 | 61.07740386 | -0.273352301 |
| homeostatic | 9dpa | 96.09149536 | 84.72651582 | 90.40900559 | -0.185644904 |
| homeostatic | 9dpa | 40.07448733 | 35.66552518 | 37.87000625 | -0.173955939 |
| homeostatic | 9dpa | 124.6596412 | 118.1740046 | 121.4168229 | -0.081269057 |
| homeostatic | 9dpa | 156.3047533 | 149.1549515 | 152.7298524 | -0.067999658 |
| homeostatic | 9dpa | 36.42836206 | 48.7701996 | 42.59928083 | 0.421536743 |
| homeostatic | 9dpa | 111.05616 | 97.55222135 | 104.3041907 | -0.187578682 |
| homeostatic | 9dpa | 31.99230955 | 29.80627618 | 30.89929286 | -0.113188441 |
| homeostatic | 9dpa | 358.5227077 | 344.5463883 | 351.534548 | -0.061012195 |
| homeostatic | 9dpa | 26.54055776 | 24.61897365 | 25.5797657 | -0.106853456 |
| homeostatic | 9dpa | 99.37254398 | 74.53974023 | 86.95614211 | -0.414072991 |
| homeostatic | 9dpa | 1016.970913 | 1049.77455 | 1033.372731 | 0.046953557 |
| homeostatic | 9dpa | 28.69844543 | 31.17879497 | 29.9386202 | 0.119844824 |
| homeostatic | 9dpa | 448.21806 | 428.7935878 | 438.5058239 | -0.064908428 |
| homeostatic | 9dpa | 59.39515829 | 62.75338885 | 61.07427357 | 0.079740461 |
| homeostatic | 9dpa | 34.16491751 | 37.26782586 | 35.71637169 | 0.129709085 |
| homeostatic | 9dpa | 98.88846145 | 92.83696687 | 95.86271416 | -0.098759522 |
| homeostatic | 9dpa | 84.13893718 | 130.3480569 | 107.243497 | 0.631624843 |
| homeostatic | 9dpa | 48.8798081 | 40.02188803 | 44.45084806 | -0.286325134 |
| homeostatic | 9dpa | 15.56029854 | 24.85989628 | 20.21009741 | 0.676329408 |
| homeostatic | 9dpa | 218.0155023 | 227.2886965 | 222.6520994 | 0.058892375 |
| homeostatic | 9dpa | 40.9257044 | 53.60792206 | 47.26681323 | 0.389950286 |
| homeostatic | 9dpa | 45.40537652 | 49.92535299 | 47.66536476 | 0.12889444 |
| homeostatic | 9dpa | 29.71353544 | 22.61855207 | 26.16604376 | -0.397189633 |
| homeostatic | 9dpa | 30.89338696 | 48.80978956 | 39.85158826 | 0.658857971 |
| homeostatic | 9dpa | 2118.036658 | 2023.146687 | 2070.591672 | -0.065834496 |
| homeostatic | 9dpa | 244.8492234 | 255.1662542 | 250.0077388 | 0.057135307 |
| homeostatic | 9dpa | 30.72181956 | 25.79396057 | 28.25789007 | -0.254064156 |
| homeostatic | 9dpa | 33.46320585 | 25.45008182 | 29.45664384 | -0.392308052 |
| homeostatic | 9dpa | 875.0591006 | 853.0437929 | 864.0514467 | -0.034762384 |
| homeostatic | 9dpa | 56.17857806 | 74.58535294 | 65.3819655 | 0.40775025 |

| | | | | | |
|---|---|---|---|---|---|
| homeostatic | 9dpa | 608.287898 | 644.0366853 | 626.1622916 | 0.081533621 |
| homeostatic | 9dpa | 27.83198433 | 33.792545 | 30.81226466 | 0.279991342 |
| homeostatic | 9dpa | 23.13312581 | 14.49095722 | 18.81204151 | -0.676285638 |
| homeostatic | 9dpa | 40.22113642 | 57.54508227 | 48.88310935 | 0.517671395 |
| homeostatic | 9dpa | 520.5731762 | 480.5168226 | 500.5449994 | -0.116510588 |
| homeostatic | 9dpa | 73.2756989 | 78.40826752 | 75.84198321 | 0.099619988 |
| homeostatic | 9dpa | 42.78820966 | 29.84869012 | 36.31844989 | -0.519298947 |
| homeostatic | 9dpa | 73.70406584 | 70.32288691 | 72.01347638 | -0.069351949 |
| homeostatic | 9dpa | 62.22754417 | 52.14327763 | 57.1854109 | -0.252980632 |
| homeostatic | 9dpa | 31.59418422 | 24.32421245 | 27.95919833 | -0.375663125 |
| homeostatic | 9dpa | 75.80714512 | 52.84435024 | 64.32574768 | -0.519824574 |
| homeostatic | 9dpa | 30.27253599 | 23.10733835 | 26.68993717 | -0.392245933 |
| homeostatic | 9dpa | 103.4586085 | 98.5415887 | 101.0000986 | -0.079232946 |
| homeostatic | 9dpa | 31.87099393 | 29.7077889 | 30.78939141 | -0.106221875 |
| homeostatic | 9dpa | 34.04795345 | 40.47028821 | 37.25912083 | 0.249542935 |
| homeostatic | 9dpa | 72.4716007 | 78.66100145 | 75.56630107 | 0.121548101 |
| homeostatic | 9dpa | 28.10936987 | 17.66724741 | 22.88830864 | -0.670848672 |
| homeostatic | 9dpa | 19346.68371 | 19992.84481 | 19669.76426 | 0.047439728 |
| homeostatic | 9dpa | 157.7894447 | 142.5846664 | 150.1870555 | -0.148604608 |
| homeostatic | 9dpa | 31.22346306 | 24.66906779 | 27.94626543 | -0.341347903 |
| homeostatic | 9dpa | 68.66244713 | 65.37232771 | 67.01738742 | -0.073347215 |
| homeostatic | 9dpa | 92.98731688 | 76.38450329 | 84.68591008 | -0.285822366 |
| homeostatic | 9dpa | 1769.578046 | 1812.10925 | 1790.843648 | 0.033395613 |
| homeostatic | 9dpa | 2851.008852 | 2902.895533 | 2876.952193 | 0.026791116 |
| homeostatic | 9dpa | 104.9814612 | 102.4185663 | 103.7000138 | -0.042335547 |
| homeostatic | 9dpa | 281.4949958 | 288.0892705 | 284.7921331 | 0.030431887 |
| homeostatic | 9dpa | 212.0574934 | 222.9727091 | 217.5151012 | 0.074708879 |
| homeostatic | 9dpa | 25.07098402 | 35.98694369 | 30.52896386 | 0.522901751 |
| homeostatic | 9dpa | 146.6843537 | 152.2255618 | 149.4549577 | 0.057681789 |
| homeostatic | 9dpa | 7.89247112 | 13.77288693 | 10.83267902 | 0.799436699 |
| homeostatic | 9dpa | 219.0512852 | 214.4135227 | 216.732404 | -0.039265552 |
| homeostatic | 9dpa | 68.5134558 | 56.72327526 | 62.61836553 | -0.27027124 |
| homeostatic | 9dpa | 35.03440242 | 55.44893511 | 45.24166877 | 0.66175188 |
| homeostatic | 9dpa | 203.5881746 | 169.3750408 | 186.4816077 | -0.26561542 |
| homeostatic | 9dpa | 203.5881746 | 169.3750408 | 186.4816077 | -0.26561542 |
| homeostatic | 9dpa | 203.5881746 | 169.3750408 | 186.4816077 | -0.26561542 |
| homeostatic | 9dpa | 98.8658712 | 107.0421442 | 102.9540077 | 0.117371487 |
| homeostatic | 9dpa | 95.73299797 | 101.0335732 | 98.38328556 | 0.078516716 |
| homeostatic | 9dpa | 23.92637864 | 37.74224941 | 30.83431403 | 0.658436387 |
| homeostatic | 9dpa | 94.99146289 | 126.7552606 | 110.8733617 | 0.416142669 |
| homeostatic | 9dpa | 241.0690573 | 247.4366428 | 244.25285 | 0.037923395 |
| homeostatic | 9dpa | 37.47763966 | 34.92713094 | 36.2023853 | -0.100328369 |
| homeostatic | 9dpa | 113.6242374 | 124.3935896 | 119.0089135 | 0.133370997 |
| homeostatic | 9dpa | 334.9354928 | 329.4478878 | 332.1916903 | -0.028402608 |
| homeostatic | 9dpa | 1283.602746 | 1242.844084 | 1263.223415 | -0.046049426 |

| | | | | | |
|---|---|---|---|---|---|
| homeostatic | 9dpa | 140.3134905 | 160.3100461 | 150.3117683 | 0.192833147 |
| homeostatic | 9dpa | 111.9381048 | 64.56529454 | 88.25169967 | -0.793768025 |
| homeostatic | 9dpa | 109.7069205 | 63.29112453 | 86.4990225 | -0.793758543 |
| homeostatic | 9dpa | 21.1384022 | 13.22877113 | 17.18358666 | -0.679296035 |
| homeostatic | 9dpa | 25.87387458 | 40.80212095 | 33.33799776 | 0.657399906 |
| homeostatic | 9dpa | 44.22214278 | 42.54398472 | 43.38306375 | -0.062306554 |
| homeostatic | 9dpa | 64.18311694 | 72.08425394 | 68.13368544 | 0.168493545 |
| homeostatic | 9dpa | 577.8564517 | 542.8097488 | 560.3331003 | -0.0896435 |
| homeostatic | 9dpa | 94.90026908 | 107.0996597 | 100.9999644 | 0.17367048 |
| homeostatic | 9dpa | 26.19677066 | 23.23019659 | 24.71348362 | -0.162858744 |
| homeostatic | 9dpa | 17.52746342 | 30.38312889 | 23.95529616 | 0.794119286 |
| homeostatic | 9dpa | 95.16510739 | 104.4615016 | 99.81330449 | 0.137733539 |
| homeostatic | 9dpa | 113.7690485 | 122.1614128 | 117.9652306 | 0.101029511 |
| homeostatic | 9dpa | 161.7734882 | 146.6794943 | 154.2264912 | -0.139331023 |
| homeostatic | 9dpa | 28.6747051 | 35.16541118 | 31.92005814 | 0.290865812 |
| homeostatic | 9dpa | 63.03187197 | 57.73289053 | 60.38238125 | -0.130598172 |
| homeostatic | 9dpa | 208.7979079 | 255.4622127 | 232.1300603 | 0.290850548 |
| homeostatic | 9dpa | 30.90247658 | 28.06537017 | 29.48392337 | -0.127889099 |
| homeostatic | 9dpa | 113.7261113 | 86.25209574 | 99.9891035 | -0.399143597 |
| homeostatic | 9dpa | 46.89206348 | 42.36367651 | 44.62786999 | -0.137828076 |
| homeostatic | 9dpa | 177.0093224 | 193.6949245 | 185.3521234 | 0.131328327 |
| homeostatic | 9dpa | 33.21403517 | 47.41058125 | 40.31230821 | 0.513925365 |
| homeostatic | 9dpa | 137.145388 | 127.3698184 | 132.2576032 | -0.106690465 |
| homeostatic | 9dpa | 156.3508644 | 148.4133066 | 152.3820855 | -0.074120259 |
| homeostatic | 9dpa | 157.7749659 | 154.4994144 | 156.1371901 | -0.040808763 |
| homeostatic | 9dpa | 845.1114223 | 808.4723474 | 826.7918849 | -0.065160013 |
| homeostatic | 9dpa | 160.8615007 | 167.0542833 | 163.957892 | 0.058156145 |
| homeostatic | 9dpa | 46.74270996 | 40.4243592 | 43.58353458 | -0.212610088 |
| homeostatic | 9dpa | 57.03403608 | 81.59588688 | 69.31496148 | 0.517259067 |
| homeostatic | 9dpa | 1564.003686 | 1488.874058 | 1526.438872 | -0.071611744 |
| homeostatic | 9dpa | 21.30616219 | 36.87303695 | 29.08959957 | 0.792101666 |
| homeostatic | 9dpa | 36.76958714 | 21.20475712 | 28.98717213 | -0.792014525 |
| homeostatic | 9dpa | 26.93796461 | 25.05050224 | 25.99423343 | -0.103645336 |
| homeostatic | 9dpa | 19.58959583 | 25.35587128 | 22.47273356 | 0.371502206 |
| homeostatic | 9dpa | 19.58959583 | 25.35587128 | 22.47273356 | 0.371502206 |
| homeostatic | 9dpa | 31.06845339 | 25.33115035 | 28.19980187 | -0.295819627 |
| homeostatic | 9dpa | 87.92446416 | 95.40526817 | 91.66486616 | 0.111614081 |
| homeostatic | 9dpa | 25.50562967 | 27.7476224 | 26.62662603 | 0.112738439 |
| homeostatic | 9dpa | 39.98963149 | 33.30770643 | 36.64866896 | -0.263033289 |
| homeostatic | 9dpa | 34.05465096 | 27.97376495 | 31.01420795 | -0.279939902 |
| homeostatic | 9dpa | 93.62889996 | 101.2859246 | 97.4574123 | 0.108928377 |
| homeostatic | 9dpa | 21.82582468 | 37.77684899 | 29.80133684 | 0.791159495 |
| homeostatic | 9dpa | 29.41156411 | 41.93706827 | 35.67431619 | 0.512213474 |
| homeostatic | 9dpa | 66.22348373 | 69.68539643 | 67.95444008 | 0.065176245 |
| homeostatic | 9dpa | 203.426432 | 324.3128518 | 263.8696419 | 0.672854531 |

| | | | | | |
|---|---|---|---|---|---|
| homeostatic | 9dpa | 50.53308715 | 47.63582016 | 49.08445366 | -0.07453972 |
| homeostatic | 9dpa | 22.59788796 | 13.02339414 | 17.81064105 | -0.791627322 |
| homeostatic | 9dpa | 19.6160888 | 14.91588877 | 17.26598878 | -0.401042683 |
| homeostatic | 9dpa | 171.5471378 | 238.8163588 | 205.1817483 | 0.477120012 |
| homeostatic | 9dpa | 65.77484253 | 113.6246196 | 89.69973107 | 0.789149994 |
| homeostatic | 9dpa | 17.78105454 | 28.56230822 | 23.17168138 | 0.682973945 |
| homeostatic | 9dpa | 49.74389505 | 44.59585999 | 47.16987752 | -0.154657582 |
| homeostatic | 9dpa | 32.6890343 | 29.31088308 | 30.99995869 | -0.155623404 |
| homeostatic | 9dpa | 15.72934267 | 20.86377044 | 18.29655655 | 0.410334547 |
| homeostatic | 9dpa | 41.01128265 | 33.63009644 | 37.32068955 | -0.288272882 |
| homeostatic | 9dpa | 60.91287533 | 42.5667383 | 51.73980682 | -0.518429369 |
| homeostatic | 9dpa | 51.10084156 | 29.5530867 | 40.32696413 | -0.788555276 |
| homeostatic | 9dpa | 286.6364202 | 410.7427843 | 348.6896023 | 0.518839942 |
| homeostatic | 9dpa | 63.69036542 | 77.61724073 | 70.65380308 | 0.286540854 |
| homeostatic | 9dpa | 234.8365081 | 231.2906267 | 233.0635674 | -0.024984294 |
| homeostatic | 9dpa | 336.6101772 | 312.0436516 | 324.3269144 | -0.110308192 |
| homeostatic | 9dpa | 367.006777 | 357.7105644 | 362.3586707 | -0.03065295 |
| homeostatic | 9dpa | 62.37725487 | 56.70960169 | 59.54342828 | -0.127092573 |
| homeostatic | 9dpa | 22.99187756 | 14.52609346 | 18.75898551 | -0.658717102 |
| homeostatic | 9dpa | 324.9773751 | 313.4121355 | 319.1947553 | -0.053017832 |
| homeostatic | 9dpa | 1599.713881 | 1571.886563 | 1585.800222 | -0.02428491 |
| homeostatic | 9dpa | 56.02240317 | 38.91141024 | 47.4669067 | -0.526069782 |
| homeostatic | 9dpa | 30.36003956 | 32.6109073 | 31.48547343 | 0.114788985 |
| homeostatic | 9dpa | 323.0426303 | 349.0350212 | 336.0388258 | 0.110842133 |
| homeostatic | 9dpa | 70.83345524 | 79.30834955 | 75.0709024 | 0.164034942 |
| homeostatic | 9dpa | 79.54293546 | 82.5195178 | 81.03122663 | 0.048751434 |
| homeostatic | 9dpa | 56.83107346 | 43.32879425 | 50.07993385 | -0.388796896 |
| homeostatic | 9dpa | 661.3836821 | 682.8709134 | 672.1272978 | 0.047428208 |
| homeostatic | 9dpa | 32.58050731 | 46.13725513 | 39.35888122 | 0.501138304 |
| homeostatic | 9dpa | 29.49356074 | 17.11349965 | 23.3035302 | -0.78756462 |
| homeostatic | 9dpa | 67.57870634 | 71.01584283 | 69.29727459 | 0.063574921 |
| homeostatic | 9dpa | 574.2672801 | 586.281634 | 580.274457 | 0.031044898 |
| homeostatic | 9dpa | 34.82633998 | 37.35629009 | 36.09131503 | 0.116815363 |
| homeostatic | 9dpa | 77.05756024 | 75.36725856 | 76.2124094 | -0.041478475 |
| homeostatic | 9dpa | 26.56344125 | 15.36092642 | 20.96218384 | -0.787261697 |
| homeostatic | 9dpa | 36.67521799 | 39.96229461 | 38.3187563 | 0.135446465 |
| homeostatic | 9dpa | 33.87586521 | 27.20949081 | 30.54267801 | -0.316950674 |
| homeostatic | 9dpa | 84.63912354 | 81.43052333 | 83.03482343 | -0.058865576 |
| homeostatic | 9dpa | 220.4720438 | 231.3953095 | 225.9336766 | 0.066732481 |
| homeostatic | 9dpa | 300.1691887 | 305.8195004 | 302.9943445 | 0.030897839 |
| homeostatic | 9dpa | 261.1559029 | 256.640605 | 258.8982539 | -0.027984687 |
| homeostatic | 9dpa | 75.40181786 | 61.45252997 | 68.42717391 | -0.296690164 |
| homeostatic | 9dpa | 23.1538505 | 36.54228313 | 29.84806681 | 0.656859542 |
| homeostatic | 9dpa | 19.07302208 | 12.01246481 | 15.54274345 | -0.66595707 |
| homeostatic | 9dpa | 30.72611531 | 37.75201022 | 34.23906277 | 0.296709627 |

| | | | | | |
|---|---|---|---|---|---|
| homeostatic | 9dpa | 36.64921331 | 31.85628253 | 34.25274792 | -0.195205734 |
| homeostatic | 9dpa | 101.71081 | 106.4479613 | 104.0793857 | 0.066700639 |
| homeostatic | 9dpa | 39.93678149 | 38.02180589 | 38.97929369 | -0.066682783 |
| homeostatic | 9dpa | 23.20895391 | 14.66871399 | 18.93883395 | -0.665799946 |
| homeostatic | 9dpa | 25.70690593 | 44.32695646 | 35.0169312 | 0.784745338 |
| homeostatic | 9dpa | 36.02829145 | 38.1856578 | 37.10697463 | 0.062279052 |
| homeostatic | 9dpa | 397.8161096 | 447.7760127 | 422.7960612 | 0.17025047 |
| homeostatic | 9dpa | 397.8161096 | 447.7760127 | 422.7960612 | 0.17025047 |
| homeostatic | 9dpa | 224.2712736 | 255.2735291 | 239.7724014 | 0.186315606 |
| homeostatic | 9dpa | 22.77541666 | 13.2081736 | 17.99179513 | -0.785636238 |
| homeostatic | 9dpa | 83.9821268 | 103.1108147 | 93.54647074 | 0.294815356 |
| homeostatic | 9dpa | 28.63449484 | 44.62187434 | 36.62818459 | 0.640076156 |
| homeostatic | 9dpa | 29.962502 | 18.86722484 | 24.41486342 | -0.664212326 |
| homeostatic | 9dpa | 189.6508769 | 183.3748325 | 186.5128547 | -0.048567981 |
| homeostatic | 9dpa | 401.6121073 | 384.0252462 | 392.8186767 | -0.064712568 |
| homeostatic | 9dpa | 305.9504683 | 350.4901566 | 328.2203125 | 0.195744034 |
| homeostatic | 9dpa | 21.98482034 | 26.33662743 | 24.16072388 | 0.261892064 |
| homeostatic | 9dpa | 105.4856854 | 101.7701641 | 103.6279247 | -0.048905082 |
| homeostatic | 9dpa | 33.93162427 | 27.52661125 | 30.72911776 | -0.299629984 |
| homeostatic | 9dpa | 37.69181001 | 39.67576481 | 38.68378741 | 0.070531462 |
| homeostatic | 9dpa | 21.39775829 | 14.94114071 | 18.1694495 | -0.51771861 |
| homeostatic | 9dpa | 36.97061151 | 23.49873814 | 30.23467482 | -0.6528687 |
| homeostatic | 9dpa | 107.6039226 | 115.8631965 | 111.7335596 | 0.102086775 |
| homeostatic | 9dpa | 109.0425483 | 116.121336 | 112.5819422 | 0.083715867 |
| homeostatic | 9dpa | 24.80490924 | 38.83133838 | 31.81812381 | 0.645542485 |
| homeostatic | 9dpa | 18.34875497 | 20.95789144 | 19.6533232 | 0.181488587 |
| homeostatic | 9dpa | 73.01632839 | 79.54461417 | 76.28047128 | 0.123225039 |
| homeostatic | 9dpa | 380.7302844 | 419.0245986 | 399.8774415 | 0.138517772 |
| homeostatic | 9dpa | 39.11171133 | 44.7454204 | 41.92856586 | 0.193254559 |
| homeostatic | 9dpa | 41.31469985 | 34.3089515 | 37.81182567 | -0.270595557 |
| homeostatic | 9dpa | 127.805486 | 96.06282498 | 111.9341555 | -0.411463324 |
| homeostatic | 9dpa | 2987.54258 | 3051.072962 | 3019.307771 | 0.030833995 |
| homeostatic | 9dpa | 34.95621082 | 29.42973847 | 32.19297465 | -0.246379617 |
| homeostatic | 9dpa | 173.7256575 | 180.6218184 | 177.1737379 | 0.053076977 |
| homeostatic | 9dpa | 16.36936851 | 28.1382197 | 22.25379411 | 0.782175084 |
| homeostatic | 9dpa | 33.96367868 | 43.73632516 | 38.85000192 | 0.365477471 |
| homeostatic | 9dpa | 44.78871367 | 41.20707805 | 42.99789586 | -0.130000848 |
| homeostatic | 9dpa | 14.71630689 | 8.515296168 | 11.61580153 | -0.783695056 |
| homeostatic | 9dpa | 42.42446545 | 44.52145837 | 43.47296191 | 0.069978425 |
| homeostatic | 9dpa | 82.76682594 | 58.28929284 | 70.52805939 | -0.504767196 |
| homeostatic | 9dpa | 54.22598189 | 44.19862703 | 49.21230446 | -0.295691199 |
| homeostatic | 9dpa | 82.75005986 | 61.92777876 | 72.33891931 | -0.418732417 |
| homeostatic | 9dpa | 36.21135071 | 47.12417635 | 41.66776353 | 0.38116505 |
| homeostatic | 9dpa | 20.8718791 | 23.30758163 | 22.08973036 | 0.145878825 |
| homeostatic | 9dpa | 491.2825902 | 508.0494196 | 499.6660049 | 0.047426714 |

| | | | | | |
|---|---|---|---|---|---|
| homeostatic | 9dpa | 18.48540392 | 15.93242297 | 17.20891344 | -0.226496162 |
| homeostatic | 9dpa | 8.874698462 | 15.26689599 | 12.07079722 | 0.781629586 |
| homeostatic | 9dpa | 160.7210169 | 164.5263253 | 162.6236711 | 0.032310311 |
| homeostatic | 9dpa | 2526.606901 | 2561.243902 | 2543.925402 | 0.019317264 |
| homeostatic | 9dpa | 39.10256955 | 36.96411752 | 38.03334354 | -0.095438157 |
| homeostatic | 9dpa | 152.3826187 | 164.6579024 | 158.5202606 | 0.112619072 |
| homeostatic | 9dpa | 79.48969673 | 74.07419642 | 76.78194658 | -0.101993947 |
| homeostatic | 9dpa | 43.71916986 | 49.27589652 | 46.49753319 | 0.173632509 |
| homeostatic | 9dpa | 48.73138719 | 51.52045631 | 50.12592175 | 0.078212752 |
| homeostatic | 9dpa | 27.32271694 | 17.32560055 | 22.32415875 | -0.657063343 |
| homeostatic | 9dpa | 42.87215562 | 67.55318953 | 55.21267258 | 0.655735981 |
| homeostatic | 9dpa | 50.61242464 | 47.27587839 | 48.94415151 | -0.107738208 |
| homeostatic | 9dpa | 29.09614593 | 20.48637071 | 24.79125832 | -0.505323114 |
| homeostatic | 9dpa | 10562.74008 | 10883.47257 | 10723.10632 | 0.043128722 |
| homeostatic | 9dpa | 35.94280356 | 31.90019566 | 33.92149961 | -0.170847569 |
| homeostatic | 9dpa | 16.67939349 | 9.684062309 | 13.1817279 | -0.77974429 |
| homeostatic | 9dpa | 36.47013031 | 38.01857394 | 37.24435212 | 0.067729379 |
| homeostatic | 9dpa | 59.4936939 | 73.34113954 | 66.41741672 | 0.300978475 |
| homeostatic | 9dpa | 30.80950787 | 28.03302141 | 29.42126464 | -0.151250665 |
| homeostatic | 9dpa | 42.49192324 | 48.91963637 | 45.7057798 | 0.208038143 |
| homeostatic | 9dpa | 99.15160839 | 81.70028008 | 90.42594424 | -0.280443134 |
| homeostatic | 9dpa | 38.81872482 | 42.90157964 | 40.86015223 | 0.136380435 |
| homeostatic | 9dpa | 490.7892086 | 498.676419 | 494.7328138 | 0.02275411 |
| homeostatic | 9dpa | 28.63839521 | 16.72767261 | 22.68303391 | -0.777579676 |
| homeostatic | 9dpa | 59.53178217 | 101.9958393 | 80.76381073 | 0.776249103 |
| homeostatic | 9dpa | 376.629465 | 388.6308528 | 382.6301589 | 0.041749131 |
| homeostatic | 9dpa | 87.01648932 | 83.75968672 | 85.38808802 | -0.045827492 |
| homeostatic | 9dpa | 20.5548009 | 15.44378167 | 17.99929128 | -0.411732979 |
| homeostatic | 9dpa | 95.4897706 | 66.6701643 | 81.07996745 | -0.519084348 |
| homeostatic | 9dpa | 126.6829177 | 118.7943289 | 122.7386233 | -0.092864942 |
| homeostatic | 9dpa | 31.77600949 | 29.08581248 | 30.43091099 | -0.127339782 |
| homeostatic | 9dpa | 24.67898944 | 32.11025676 | 28.3946231 | 0.377416963 |
| homeostatic | 9dpa | 77.57945601 | 69.62527664 | 73.60236632 | -0.153924602 |
| homeostatic | 9dpa | 78.3453015 | 49.82619657 | 64.08574903 | -0.65293459 |
| homeostatic | 9dpa | 33.7276016 | 31.70394704 | 32.71577432 | -0.079590094 |
| homeostatic | 9dpa | 26.8778723 | 25.03171845 | 25.95479537 | -0.109125555 |
| homeostatic | 9dpa | 22.62422838 | 17.04180775 | 19.83301806 | -0.411613274 |
| homeostatic | 9dpa | 22.18674616 | 37.96511839 | 30.07593227 | 0.775841868 |
| homeostatic | 9dpa | 163.2477855 | 172.6200938 | 167.9339397 | 0.080511472 |
| homeostatic | 9dpa | 6963.017025 | 6870.808964 | 6916.912995 | -0.019286371 |
| homeostatic | 9dpa | 103.5699455 | 99.56787859 | 101.5689121 | -0.057254406 |
| homeostatic | 9dpa | 51.38476496 | 54.61327241 | 52.99901869 | 0.079676971 |
| homeostatic | 9dpa | 11.27495874 | 19.32556906 | 15.3002639 | 0.77653006 |
| homeostatic | 9dpa | 115.0676673 | 87.44074874 | 101.254208 | -0.396821718 |
| homeostatic | 9dpa | 2631.89125 | 2690.269958 | 2661.080604 | 0.0313268 |

| | | | | | |
|---|---|---|---|---|---|
| homeostatic | 9dpa | 112.7943241 | 85.13721719 | 98.96577066 | -0.405789708 |
| homeostatic | 9dpa | 96.47065781 | 104.4524962 | 100.461577 | 0.114118176 |
| homeostatic | 9dpa | 755.4967534 | 737.8975911 | 746.6971723 | -0.0339612 |
| homeostatic | 9dpa | 38.39660282 | 32.08823307 | 35.24241794 | -0.256141783 |
| homeostatic | 9dpa | 41.6236876 | 39.83305178 | 40.72836969 | -0.071799593 |
| homeostatic | 9dpa | 25.57382983 | 28.92650679 | 27.25016831 | 0.175178742 |
| homeostatic | 9dpa | 19.8723907 | 16.94442267 | 18.40840669 | -0.231193423 |
| homeostatic | 9dpa | 24.23154292 | 28.81188222 | 26.52171257 | 0.250006815 |
| homeostatic | 9dpa | 27.88553049 | 36.23151898 | 32.05852474 | 0.378406885 |
| homeostatic | 9dpa | 123.8140689 | 117.0213705 | 120.4177197 | -0.084173029 |
| homeostatic | 9dpa | 23.09173753 | 39.4578463 | 31.27479191 | 0.773278041 |
| homeostatic | 9dpa | 582.1360829 | 548.9573386 | 565.5467107 | -0.086073377 |
| homeostatic | 9dpa | 28.02749051 | 40.38823512 | 34.20786281 | 0.52787836 |
| homeostatic | 9dpa | 588.0658112 | 463.2256121 | 525.6457117 | -0.344191757 |
| homeostatic | 9dpa | 33.87580175 | 31.601805 | 32.73880337 | -0.103435719 |
| homeostatic | 9dpa | 360.4258132 | 370.3582938 | 365.3920535 | 0.040598182 |
| homeostatic | 9dpa | 85.11941223 | 93.27991414 | 89.19966319 | 0.127775573 |
| homeostatic | 9dpa | 58.28632081 | 47.45548413 | 52.87090247 | -0.2961542 |
| homeostatic | 9dpa | 29.51257196 | 27.1988902 | 28.35573108 | -0.117777473 |
| homeostatic | 9dpa | 64.23296309 | 61.32377177 | 62.77836743 | -0.068293779 |
| homeostatic | 9dpa | 16.67523957 | 9.779142658 | 13.22719111 | -0.773908436 |
| homeostatic | 9dpa | 63.48399785 | 77.12157755 | 70.3027877 | 0.282643004 |
| homeostatic | 9dpa | 28.34501295 | 20.02024028 | 24.18262661 | -0.504851667 |
| homeostatic | 9dpa | 121.4877865 | 108.0066507 | 114.7472186 | -0.172907349 |
| homeostatic | 9dpa | 240.8512334 | 231.9186826 | 236.384958 | -0.049515565 |
| homeostatic | 9dpa | 97.41532888 | 87.66314956 | 92.53923922 | -0.149235023 |
| homeostatic | 9dpa | 72.62092231 | 75.92328233 | 74.27210232 | 0.052944224 |
| homeostatic | 9dpa | 30.02009124 | 31.83021945 | 30.92515534 | 0.094644229 |
| homeostatic | 9dpa | 96.36677351 | 90.00764858 | 93.18721105 | -0.098317302 |
| homeostatic | 9dpa | 81.93569685 | 106.7066963 | 94.32119659 | 0.381307465 |
| homeostatic | 9dpa | 527.7338768 | 501.9172962 | 514.8255865 | -0.072025882 |
| homeostatic | 9dpa | 30.32529386 | 51.70165378 | 41.01347382 | 0.770307863 |
| homeostatic | 9dpa | 28.63839521 | 44.76881113 | 36.70360317 | 0.642949239 |
| homeostatic | 9dpa | 99.32784531 | 107.193115 | 103.2604801 | 0.111851255 |
| homeostatic | 9dpa | 48.43732455 | 52.8400953 | 50.63870992 | 0.122153259 |
| homeostatic | 9dpa | 127.656095 | 116.1923449 | 121.9242199 | -0.13869639 |
| homeostatic | 9dpa | 7.794937386 | 13.2969589 | 10.54594814 | 0.772755377 |
| homeostatic | 9dpa | 157.8382919 | 144.0667107 | 150.9525013 | -0.13098371 |
| homeostatic | 9dpa | 14.43194719 | 24.63654845 | 19.53424782 | 0.770851728 |
| homeostatic | 9dpa | 657.3156164 | 628.2731133 | 642.7943649 | -0.064694267 |
| homeostatic | 9dpa | 163.334627 | 171.1931629 | 167.263895 | 0.06930924 |
| homeostatic | 9dpa | 34.20162268 | 24.03814311 | 29.11988289 | -0.509369061 |
| homeostatic | 9dpa | 66.22651062 | 80.45684754 | 73.34167908 | 0.281331928 |
| homeostatic | 9dpa | 10.37296204 | 17.7127369 | 14.04284947 | 0.77102849 |
| homeostatic | 9dpa | 16.93416712 | 22.08253481 | 19.50835096 | 0.387937748 |

| | | | | | |
|---|---|---|---|---|---|
| homeostatic | 9dpa | 67.98620724 | 82.03127755 | 75.0087424 | 0.271582119 |
| homeostatic | 9dpa | 67.98620724 | 82.03127755 | 75.0087424 | 0.271582119 |
| homeostatic | 9dpa | 67.98620724 | 82.03127755 | 75.0087424 | 0.271582119 |
| homeostatic | 9dpa | 753.1053897 | 725.4770036 | 739.2911967 | -0.054204116 |
| homeostatic | 9dpa | 170.7484431 | 155.9016298 | 163.3250365 | -0.129122456 |
| homeostatic | 9dpa | 88.83576636 | 96.66399718 | 92.74988177 | 0.116950332 |
| homeostatic | 9dpa | 27.2882792 | 38.32839981 | 32.80833951 | 0.491328416 |
| homeostatic | 9dpa | 683.9996547 | 694.1421716 | 689.0709131 | 0.024987317 |
| homeostatic | 9dpa | 23.86373573 | 27.593966 | 25.72885087 | 0.200789956 |
| homeostatic | 9dpa | 155.6784565 | 150.5423894 | 153.110423 | -0.045038892 |
| homeostatic | 9dpa | 31.3311221 | 18.36632507 | 24.84872358 | -0.768440022 |
| homeostatic | 9dpa | 48.57659675 | 75.44429621 | 62.01044648 | 0.635813567 |
| homeostatic | 9dpa | 62.48962205 | 55.95737814 | 59.2235001 | -0.165627988 |
| homeostatic | 9dpa | 3914.972278 | 3864.244207 | 3889.608242 | -0.018546453 |
| homeostatic | 9dpa | 23.23370825 | 20.32524069 | 21.77947447 | -0.189564096 |
| homeostatic | 9dpa | 25.15656871 | 30.22079382 | 27.68868126 | 0.26446744 |
| homeostatic | 9dpa | 139.7016801 | 170.9828862 | 155.3422832 | 0.291182238 |
| homeostatic | 9dpa | 62.89149974 | 66.40666219 | 64.64908097 | 0.069228028 |
| homeostatic | 9dpa | 1127.171976 | 1110.810858 | 1118.991417 | -0.020383205 |
| homeostatic | 9dpa | 1485.358394 | 1446.075701 | 1465.717047 | -0.038725077 |
| homeostatic | 9dpa | 690.9324248 | 670.4177317 | 680.6750783 | -0.042963451 |
| homeostatic | 9dpa | 10.91291234 | 18.59699378 | 14.75495306 | 0.768516942 |
| homeostatic | 9dpa | 147.0886393 | 152.8723329 | 149.9804861 | 0.044038684 |
| homeostatic | 9dpa | 175.93041 | 210.0463429 | 192.9883765 | 0.256156584 |
| homeostatic | 9dpa | 41.60061848 | 53.78093627 | 47.69077738 | 0.371572043 |
| homeostatic | 9dpa | 9813.370826 | 9651.32731 | 9732.349068 | -0.023753435 |
| homeostatic | 9dpa | 98.09195532 | 75.47942466 | 86.78568999 | -0.378038738 |
| homeostatic | 9dpa | 1920.980529 | 2199.879552 | 2060.430041 | 0.195426621 |
| homeostatic | 9dpa | 34.43674927 | 32.34074836 | 33.38874881 | -0.087621694 |
| homeostatic | 9dpa | 28.79418031 | 31.70311684 | 30.24864858 | 0.131046427 |
| homeostatic | 9dpa | 1433.462422 | 1403.578358 | 1418.52039 | -0.030681924 |
| homeostatic | 9dpa | 341.0555612 | 328.2313378 | 334.6434495 | -0.058564732 |
| homeostatic | 9dpa | 675.8105413 | 691.2525041 | 683.5315227 | 0.034688331 |
| homeostatic | 9dpa | 28.58970414 | 27.21496047 | 27.90233231 | -0.064867671 |
| homeostatic | 9dpa | 48.84827428 | 69.25340131 | 59.0508378 | 0.50333808 |
| homeostatic | 9dpa | 33.15205747 | 23.6430633 | 28.39756039 | -0.485224954 |
| homeostatic | 9dpa | 201.9710289 | 194.4186453 | 198.1948371 | -0.050290232 |
| homeostatic | 9dpa | 47.60845476 | 39.42876683 | 43.5186108 | -0.270391562 |
| homeostatic | 9dpa | 62.17306606 | 57.18660845 | 59.67983726 | -0.12339906 |
| homeostatic | 9dpa | 54.74392801 | 48.85063995 | 51.79728398 | -0.16206562 |
| homeostatic | 9dpa | 51.76088288 | 49.64948491 | 50.7051839 | -0.048626052 |
| homeostatic | 9dpa | 53.0836611 | 45.81054468 | 49.44710289 | -0.217805109 |
| homeostatic | 9dpa | 90.03346077 | 75.07204203 | 82.5527514 | -0.263990373 |
| homeostatic | 9dpa | 19.33162837 | 23.44633334 | 21.38898085 | 0.282708644 |
| homeostatic | 9dpa | 64.02103738 | 59.49882642 | 61.7599319 | -0.109776744 |

| | | | | | |
|---|---|---|---|---|---|
| homeostatic | 9dpa | 94.29543167 | 88.71452748 | 91.50497957 | -0.094609823 |
| homeostatic | 9dpa | 66.37930334 | 50.8566831 | 58.61799322 | -0.385122255 |
| homeostatic | 9dpa | 69.24531605 | 57.61700864 | 63.43116235 | -0.263714475 |
| homeostatic | 9dpa | 120.9233028 | 99.80159367 | 110.3624482 | -0.278303463 |
| homeostatic | 9dpa | 12.8246764 | 18.21850414 | 15.52159027 | 0.506049875 |
| homeostatic | 9dpa | 8.874698462 | 15.07453341 | 11.97461594 | 0.766510282 |
| homeostatic | 9dpa | 128.692953 | 115.0965714 | 121.8947622 | -0.160026414 |
| homeostatic | 9dpa | 299.0881345 | 306.4589378 | 302.7735362 | 0.033852931 |
| homeostatic | 9dpa | 96.34039274 | 86.41220758 | 91.37630016 | -0.156476727 |
| homeostatic | 9dpa | 28.09960829 | 25.57894287 | 26.83927558 | -0.14103325 |
| homeostatic | 9dpa | 28.41455117 | 16.69665915 | 22.55560516 | -0.764442315 |
| homeostatic | 9dpa | 19.47685664 | 14.89294462 | 17.18490063 | -0.388026684 |
| homeostatic | 9dpa | 591.0702586 | 575.5507755 | 583.310517 | -0.038141904 |
| homeostatic | 9dpa | 25.11706781 | 17.93217067 | 21.52461924 | -0.487135201 |
| homeostatic | 9dpa | 15.66260206 | 9.183162534 | 12.4228823 | -0.765499108 |
| homeostatic | 9dpa | 191.1463497 | 180.988835 | 186.0675924 | -0.081056977 |
| homeostatic | 9dpa | 63.19710682 | 55.74906427 | 59.47308554 | -0.173435962 |
| homeostatic | 9dpa | 29.04250328 | 26.6720309 | 27.85726709 | -0.129116554 |
| homeostatic | 9dpa | 101.1238215 | 155.3017707 | 128.2127961 | 0.619038762 |
| homeostatic | 9dpa | 384.4290828 | 365.7460841 | 375.0875835 | -0.072117181 |
| homeostatic | 9dpa | 35.30722382 | 26.79766211 | 31.05244297 | -0.398472361 |
| homeostatic | 9dpa | 54.80809991 | 78.2174915 | 66.5127957 | 0.513358296 |
| homeostatic | 9dpa | 9.152032789 | 14.67964732 | 11.91584005 | 0.68076481 |
| homeostatic | 9dpa | 99.86563553 | 107.6396031 | 103.7526193 | 0.112306707 |
| homeostatic | 9dpa | 1849.004817 | 1823.147113 | 1836.075965 | -0.020098362 |
| homeostatic | 9dpa | 52.68644168 | 75.33894054 | 64.01269111 | 0.515268863 |
| homeostatic | 9dpa | 23.85075212 | 40.43519577 | 32.14297395 | 0.762227285 |
| homeostatic | 9dpa | 2273.966219 | 2252.44737 | 2263.206794 | -0.013945949 |
| homeostatic | 9dpa | 53.02500139 | 34.30801532 | 43.66650836 | -0.6280629 |
| homeostatic | 9dpa | 35.48085128 | 43.20506888 | 39.34296008 | 0.281698279 |
| homeostatic | 9dpa | 48.04068456 | 45.27527671 | 46.65798064 | -0.086722051 |
| homeostatic | 9dpa | 518.1789843 | 414.0724653 | 466.1257248 | -0.323633258 |
| homeostatic | 9dpa | 30.80673421 | 37.26468487 | 34.03570954 | 0.277157562 |
| homeostatic | 9dpa | 35.02051617 | 30.2257194 | 32.62311778 | -0.198876174 |
| homeostatic | 9dpa | 757.8378445 | 745.6337955 | 751.73582 | -0.023877293 |
| homeostatic | 9dpa | 98.50487885 | 102.5409743 | 100.5229266 | 0.054437637 |
| homeostatic | 9dpa | 80.01824373 | 103.7022998 | 91.86027176 | 0.374322364 |
| homeostatic | 9dpa | 54.44348736 | 58.59261799 | 56.51805267 | 0.099300894 |
| homeostatic | 9dpa | 27.0511433 | 45.83973121 | 36.44543725 | 0.760075495 |
| homeostatic | 9dpa | 93.89728773 | 88.76911193 | 91.33319983 | -0.084855691 |
| homeostatic | 9dpa | 97.37479679 | 57.5194148 | 77.4471058 | -0.759091163 |
| homeostatic | 9dpa | 1022.628865 | 1043.586269 | 1033.107567 | 0.027982878 |
| homeostatic | 9dpa | 21.98087123 | 24.40096363 | 23.19091743 | 0.152572566 |
| homeostatic | 9dpa | 40.16878342 | 42.9755112 | 41.57214731 | 0.089077074 |
| homeostatic | 9dpa | 277.33475 | 300.8120798 | 289.0734149 | 0.116296599 |

| | | | | | |
|---|---|---|---|---|---|
| homeostatic | 9dpa | 53.88715732 | 48.17239514 | 51.02977623 | -0.154288619 |
| homeostatic | 9dpa | 36.09479328 | 25.61142772 | 30.8531105 | -0.495254819 |
| homeostatic | 9dpa | 70.25539572 | 73.41228813 | 71.83384193 | 0.053629042 |
| homeostatic | 9dpa | 27.45824297 | 25.75516697 | 26.60670497 | -0.087430639 |
| homeostatic | 9dpa | 29.05442737 | 49.08817791 | 39.07130264 | 0.757624967 |
| homeostatic | 9dpa | 24.95419882 | 17.78051588 | 21.36735735 | -0.489330285 |
| homeostatic | 9dpa | 226.4920342 | 233.7872024 | 230.1396183 | 0.045277844 |
| homeostatic | 9dpa | 92.68998687 | 98.3389436 | 95.51446523 | 0.086288706 |
| homeostatic | 9dpa | 66.37779491 | 76.88578292 | 71.63178892 | 0.212649501 |
| homeostatic | 9dpa | 133.8632103 | 124.7378832 | 129.3005468 | -0.099151225 |
| homeostatic | 9dpa | 28.44679692 | 20.31846218 | 24.38262955 | -0.482848318 |
| homeostatic | 9dpa | 8.568968645 | 14.50658302 | 11.53777583 | 0.759241133 |
| homeostatic | 9dpa | 24.71147586 | 17.61116165 | 21.16131875 | -0.488758555 |
| homeostatic | 9dpa | 93.1525682 | 82.29354345 | 87.72305583 | -0.178611778 |
| homeostatic | 9dpa | 585.0704446 | 573.4121159 | 579.2412803 | -0.026776176 |
| homeostatic | 9dpa | 21.29088231 | 26.65000027 | 23.97044129 | 0.32576063 |
| homeostatic | 9dpa | 74.84364629 | 69.43740586 | 72.14052608 | -0.101226853 |
| homeostatic | 9dpa | 141.1390734 | 155.1338601 | 148.1364667 | 0.137450571 |
| homeostatic | 9dpa | 15.88151729 | 22.24216258 | 19.06183994 | 0.485557692 |
| homeostatic | 9dpa | 776.8986131 | 750.6556305 | 763.7771218 | -0.04814396 |
| homeostatic | 9dpa | 149.9179364 | 158.2299588 | 154.0739476 | 0.073781379 |
| homeostatic | 9dpa | 92.42911405 | 83.66647736 | 88.04779571 | -0.145348042 |
| homeostatic | 9dpa | 202.8605156 | 191.1132082 | 196.9868619 | -0.08706963 |
| homeostatic | 9dpa | 23.54777747 | 33.22288414 | 28.3853308 | 0.495672165 |
| homeostatic | 9dpa | 24.26652105 | 37.44678317 | 30.85665211 | 0.625115046 |
| homeostatic | 9dpa | 51.84195464 | 45.88748761 | 48.86472112 | -0.170230406 |
| homeostatic | 9dpa | 34.49849944 | 58.2077164 | 46.35310792 | 0.755065784 |
| homeostatic | 9dpa | 14.10632955 | 22.1378908 | 18.12211017 | 0.648923379 |
| homeostatic | 9dpa | 23.63528522 | 30.33361712 | 26.98445117 | 0.362218515 |
| homeostatic | 9dpa | 34.19887051 | 26.06374678 | 30.13130864 | -0.394221618 |
| homeostatic | 9dpa | 42.24979054 | 59.25928354 | 50.75453704 | 0.488856871 |
| homeostatic | 9dpa | 36.64215879 | 39.94770635 | 38.29493257 | 0.126201741 |
| homeostatic | 9dpa | 30.31122381 | 17.95435012 | 24.13278696 | -0.755051632 |
| homeostatic | 9dpa | 26.91326608 | 28.88997367 | 27.90161987 | 0.11620655 |
| homeostatic | 9dpa | 58.17317457 | 55.63762566 | 56.90540011 | -0.052832186 |
| homeostatic | 9dpa | 174.6115175 | 182.5926004 | 178.6020589 | 0.066277148 |
| homeostatic | 9dpa | 162.4072608 | 159.6678754 | 161.0375681 | -0.025595956 |
| homeostatic | 9dpa | 48.1619094 | 52.38528494 | 50.27359717 | 0.116331216 |
| homeostatic | 9dpa | 33.68754306 | 36.14658336 | 34.91706321 | 0.084618596 |
| homeostatic | 9dpa | 129.3084456 | 98.75099404 | 114.0297198 | -0.388973192 |
| homeostatic | 9dpa | 310.9869396 | 324.6799191 | 317.8334293 | 0.065213361 |
| homeostatic | 9dpa | 25.41893541 | 22.9439821 | 24.18145876 | -0.139899897 |
| homeostatic | 9dpa | 3287.386231 | 3333.343102 | 3310.364667 | 0.019663098 |
| homeostatic | 9dpa | 271.9785634 | 279.2197648 | 275.5991641 | 0.031876708 |
| homeostatic | 9dpa | 35.90854791 | 32.78019586 | 34.34437189 | -0.136268991 |

| | | | | | |
|---|---|---|---|---|---|
| homeostatic | 9dpa | 18.44363631 | 26.00606982 | 22.22485307 | 0.495433019 |
| homeostatic | 9dpa | 23.85075212 | 40.14662859 | 31.99869035 | 0.752501767 |
| homeostatic | 9dpa | 654.1259242 | 588.5276105 | 621.3267674 | -0.15316299 |
| homeostatic | 9dpa | 198.8053251 | 187.2851805 | 193.0452528 | -0.081741788 |
| homeostatic | 9dpa | 96.02669454 | 87.61923725 | 91.8229659 | -0.135098428 |
| homeostatic | 9dpa | 23.50755568 | 27.47876583 | 25.49316075 | 0.223225307 |
| homeostatic | 9dpa | 231.0522603 | 238.5179012 | 234.7850807 | 0.048540284 |
| homeostatic | 9dpa | 29.24241972 | 37.76952583 | 33.50597278 | 0.371039956 |
| homeostatic | 9dpa | 1212.816958 | 1401.094186 | 1306.955572 | 0.208277388 |
| homeostatic | 9dpa | 27.99130142 | 39.10575351 | 33.54852747 | 0.482613513 |
| homeostatic | 9dpa | 128.0333762 | 97.10930686 | 112.5713415 | -0.399707325 |
| homeostatic | 9dpa | 256.4767179 | 246.5382036 | 251.5074608 | -0.05640755 |
| homeostatic | 9dpa | 16.37479844 | 9.684062309 | 13.02943037 | -0.753170508 |
| homeostatic | 9dpa | 23.41003667 | 16.84058063 | 20.12530865 | -0.47167599 |
| homeostatic | 9dpa | 472.8082545 | 448.4434928 | 460.6258737 | -0.07614085 |
| homeostatic | 9dpa | 49.28001828 | 37.85828089 | 43.56914959 | -0.381078745 |
| homeostatic | 9dpa | 1014.206235 | 1028.975528 | 1021.590881 | 0.022899317 |
| homeostatic | 9dpa | 152.5259356 | 143.4785854 | 148.0022605 | -0.090364213 |
| homeostatic | 9dpa | 291.8345375 | 286.0400724 | 288.9373049 | -0.023815416 |
| homeostatic | 9dpa | 18.14217446 | 11.575831 | 14.85900273 | -0.64866187 |
| homeostatic | 9dpa | 25.36595543 | 19.66461541 | 22.51528542 | -0.370281425 |
| homeostatic | 9dpa | 281.5684005 | 262.6881251 | 272.1282628 | -0.101855475 |
| homeostatic | 9dpa | 22.58503062 | 13.44632115 | 18.01567588 | -0.751349931 |
| homeostatic | 9dpa | 48.82233756 | 53.15515924 | 50.9887484 | 0.121368696 |
| homeostatic | 9dpa | 85.35372521 | 110.8003632 | 98.0770442 | 0.376377841 |
| homeostatic | 9dpa | 30.99010142 | 27.56376211 | 29.27693176 | -0.17339153 |
| homeostatic | 9dpa | 265.1796531 | 287.4511931 | 276.3154231 | 0.116302213 |
| homeostatic | 9dpa | 41.09578462 | 39.01373713 | 40.05476087 | -0.059610381 |
| homeostatic | 9dpa | 274.0474606 | 281.2541267 | 277.6507936 | 0.033051062 |
| homeostatic | 9dpa | 28.48999342 | 39.68140686 | 34.08570014 | 0.479928276 |
| homeostatic | 9dpa | 62.76206994 | 105.4568798 | 84.10947488 | 0.748654949 |
| homeostatic | 9dpa | 28.31682211 | 43.44762659 | 35.88222435 | 0.61692219 |
| homeostatic | 9dpa | 41.21980142 | 43.5641099 | 42.39195566 | 0.061233948 |
| homeostatic | 9dpa | 102.8895301 | 123.2889818 | 113.089256 | 0.260217848 |
| homeostatic | 9dpa | 242.742881 | 261.7313783 | 252.2371296 | 0.107998268 |
| homeostatic | 9dpa | 33.89253772 | 24.3083197 | 29.10042871 | -0.482024353 |
| homeostatic | 9dpa | 67.40238316 | 72.28980633 | 69.84609475 | 0.090929076 |
| homeostatic | 9dpa | 67.67748469 | 73.78850187 | 70.73299328 | 0.12914161 |
| homeostatic | 9dpa | 316.8598328 | 305.5639817 | 311.2119073 | -0.049211103 |
| homeostatic | 9dpa | 37.64476413 | 22.37352327 | 30.0091437 | -0.748644311 |
| homeostatic | 9dpa | 58.17411894 | 62.06449562 | 60.11930728 | 0.090761993 |
| homeostatic | 9dpa | 21.1412594 | 25.00664542 | 23.07395241 | 0.24128381 |
| homeostatic | 9dpa | 82.62993213 | 79.11148867 | 80.8707104 | -0.061523432 |
| homeostatic | 9dpa | 16.33168925 | 9.684062309 | 13.00787578 | -0.749617636 |
| homeostatic | 9dpa | 123.1442977 | 87.2085416 | 105.1764196 | -0.49731905 |

| | | | | | |
|---|---|---|---|---|---|
| homeostatic | 9dpa | 21.09470728 | 32.42932715 | 26.76201722 | 0.619697473 |
| homeostatic | 9dpa | 32.93329784 | 46.27739606 | 39.60534695 | 0.490536207 |
| homeostatic | 9dpa | 134.2809451 | 136.6078135 | 135.4443793 | 0.03638235 |
| homeostatic | 9dpa | 21.72398802 | 24.4667966 | 23.09539231 | 0.170098156 |
| homeostatic | 9dpa | 20.13419034 | 31.38122984 | 25.75771009 | 0.638545775 |
| homeostatic | 9dpa | 37.3743681 | 30.90617767 | 34.14027288 | -0.2728454 |
| homeostatic | 9dpa | 104.504323 | 94.74064974 | 99.62248636 | -0.142833313 |
| homeostatic | 9dpa | 35.64264832 | 27.87349436 | 31.75807134 | -0.353784518 |
| homeostatic | 9dpa | 38.40293373 | 27.59701037 | 32.99997205 | -0.474626824 |
| homeostatic | 9dpa | 13.71806689 | 21.69747277 | 17.70776983 | 0.659985101 |
| homeostatic | 9dpa | 2501.910354 | 2528.575306 | 2515.24283 | 0.015727979 |
| homeostatic | 9dpa | 51.07361538 | 72.28435185 | 61.67898362 | 0.500504035 |
| homeostatic | 9dpa | 195.7518237 | 204.3716878 | 200.0617557 | 0.06279931 |
| homeostatic | 9dpa | 56.61825176 | 40.61223779 | 48.61524478 | -0.48007349 |
| homeostatic | 9dpa | 96.01635455 | 74.10380236 | 85.06007846 | -0.374484673 |
| homeostatic | 9dpa | 6239.475502 | 6631.313742 | 6435.394622 | 0.087803789 |
| homeostatic | 9dpa | 690.1090408 | 721.4826849 | 705.7958628 | 0.065066828 |
| homeostatic | 9dpa | 29.95210731 | 50.21225026 | 40.08217878 | 0.745168079 |
| homeostatic | 9dpa | 113718.8483 | 111998.0818 | 112858.465 | -0.02198036 |
| homeostatic | 9dpa | 123.8063355 | 117.7601302 | 120.7832329 | -0.062976103 |
| homeostatic | 9dpa | 37.08271252 | 45.15905406 | 41.12088329 | 0.285638175 |
| homeostatic | 9dpa | 41.65700483 | 32.50813281 | 37.08256882 | -0.359510325 |
| homeostatic | 9dpa | 30.44218132 | 27.05646774 | 28.74932453 | -0.175937795 |
| homeostatic | 9dpa | 127.9202064 | 135.8769378 | 131.8985721 | 0.083158209 |
| homeostatic | 9dpa | 107.1697715 | 110.9188796 | 109.0443255 | 0.034319348 |
| homeostatic | 9dpa | 25.25590759 | 15.06779774 | 20.16185266 | -0.745204708 |
| homeostatic | 9dpa | 23.3870472 | 32.61371627 | 28.00038174 | 0.480976488 |
| homeostatic | 9dpa | 28.63839521 | 43.74852097 | 36.19345809 | 0.610773665 |
| homeostatic | 9dpa | 1089.584364 | 1117.689757 | 1103.637061 | 0.035654107 |
| homeostatic | 9dpa | 30.9467731 | 33.58933383 | 32.26805347 | 0.109750988 |
| homeostatic | 9dpa | 79.94844052 | 66.90393546 | 73.42618799 | -0.258165302 |
| homeostatic | 9dpa | 116.7477483 | 82.84524425 | 99.79649627 | -0.494886 |
| homeostatic | 9dpa | 71.93423678 | 120.4239408 | 96.17908878 | 0.742892765 |
| homeostatic | 9dpa | 31.68978404 | 30.30757711 | 30.99868058 | -0.068469347 |
| homeostatic | 9dpa | 22.51556675 | 18.46720535 | 20.49138605 | -0.287336841 |
| homeostatic | 9dpa | 18.59986926 | 22.69076522 | 20.64531724 | 0.284917416 |
| homeostatic | 9dpa | 84.96309987 | 77.77874012 | 81.37092 | -0.131727373 |
| homeostatic | 9dpa | 11.64804173 | 19.5137884 | 15.58091507 | 0.744703762 |
| homeostatic | 9dpa | 1197.725518 | 1179.529122 | 1188.62732 | -0.022828602 |
| homeostatic | 9dpa | 44.1852242 | 37.12921378 | 40.65721899 | -0.248135068 |
| homeostatic | 9dpa | 61.48038424 | 50.95570787 | 56.21804606 | -0.271241757 |
| homeostatic | 9dpa | 35.92347391 | 38.41590975 | 37.16969183 | 0.097361013 |
| homeostatic | 9dpa | 108.6093492 | 104.7352951 | 106.6723221 | -0.057297476 |
| homeostatic | 9dpa | 108.6093492 | 104.7352951 | 106.6723221 | -0.057297476 |
| homeostatic | 9dpa | 108.6093492 | 104.7352951 | 106.6723221 | -0.057297476 |

| | | | | | |
|---|---|---|---|---|---|
| homeostatic | 9dpa | 108.6093492 | 104.7352951 | 106.6723221 | -0.057297476 |
| homeostatic | 9dpa | 31.48197463 | 29.19816886 | 30.34007174 | -0.127312981 |
| homeostatic | 9dpa | 47.69454845 | 39.90122002 | 43.79788424 | -0.254776148 |
| homeostatic | 9dpa | 50.01499496 | 42.02240451 | 46.01869974 | -0.254175524 |
| homeostatic | 9dpa | 105.7979364 | 114.5216569 | 110.1597966 | 0.116274847 |
| homeostatic | 9dpa | 74.47711134 | 97.48698033 | 85.98204584 | 0.388015305 |
| homeostatic | 9dpa | 44.52656162 | 31.84801336 | 38.18728749 | -0.484681373 |
| homeostatic | 9dpa | 68.56843437 | 60.10030754 | 64.33437096 | -0.185398301 |
| homeostatic | 9dpa | 33.06071377 | 34.71152126 | 33.88611752 | 0.068460647 |
| homeostatic | 9dpa | 42.85309791 | 47.70484891 | 45.27897341 | 0.14923084 |
| homeostatic | 9dpa | 28.68230872 | 47.97891867 | 38.33061369 | 0.741107585 |
| homeostatic | 9dpa | 10.81603875 | 18.096094 | 14.45606638 | 0.742823926 |
| homeostatic | 9dpa | 78.36921163 | 75.24217679 | 76.80569421 | -0.071195857 |
| homeostatic | 9dpa | 75.61153426 | 53.73889641 | 64.67521533 | -0.491603491 |
| homeostatic | 9dpa | 135.1270113 | 112.7720346 | 123.9495229 | -0.259989237 |
| homeostatic | 9dpa | 53.35567036 | 49.29124637 | 51.32345837 | -0.116899001 |
| homeostatic | 9dpa | 29.43193509 | 32.12339962 | 30.77766736 | 0.123848728 |
| homeostatic | 9dpa | 66.24724949 | 61.84146563 | 64.04435756 | -0.108162919 |
| homeostatic | 9dpa | 34.48507062 | 24.59575214 | 29.54041138 | -0.488501408 |
| homeostatic | 9dpa | 51.93888404 | 56.80414015 | 54.37151209 | 0.128983688 |
| homeostatic | 9dpa | 2298.523172 | 2243.478393 | 2271.000783 | -0.03422672 |
| homeostatic | 9dpa | 74.7981559 | 48.74194315 | 61.77004953 | -0.616915683 |
| homeostatic | 9dpa | 28.20792128 | 16.86362574 | 22.53577351 | -0.739787829 |
| homeostatic | 9dpa | 89.75256607 | 96.97364255 | 93.36310431 | 0.108525736 |
| homeostatic | 9dpa | 365.2955685 | 395.2952097 | 380.2953891 | 0.112308132 |
| homeostatic | 9dpa | 1155.323589 | 1132.977362 | 1144.150475 | -0.02601527 |
| homeostatic | 9dpa | 23.14680719 | 18.78815736 | 20.96748227 | -0.305747577 |
| homeostatic | 9dpa | 73.39796701 | 71.54734412 | 72.47265557 | -0.040734231 |
| homeostatic | 9dpa | 22.61739623 | 28.94994053 | 25.78366838 | 0.355025295 |
| homeostatic | 9dpa | 47.18764834 | 33.57340358 | 40.38052596 | -0.489353353 |
| homeostatic | 9dpa | 22.85716639 | 17.87813447 | 20.36765043 | -0.354117475 |
| homeostatic | 9dpa | 105.1204763 | 97.56421501 | 101.3423456 | -0.114870768 |
| homeostatic | 9dpa | 32.45339735 | 21.16593241 | 26.80966488 | -0.616181183 |
| homeostatic | 9dpa | 26.55307869 | 29.88867436 | 28.22087653 | 0.163274899 |
| homeostatic | 9dpa | 1673.948485 | 1695.831999 | 1684.890242 | 0.02051515 |
| homeostatic | 9dpa | 21.31904762 | 17.24123612 | 19.28014187 | -0.311016732 |
| homeostatic | 9dpa | 64.58654416 | 66.6915972 | 65.63907068 | 0.047990006 |
| homeostatic | 9dpa | 135.2482679 | 126.2878787 | 130.7680733 | -0.099578221 |
| homeostatic | 9dpa | 135.2482679 | 126.2878787 | 130.7680733 | -0.099578221 |
| homeostatic | 9dpa | 135.2482679 | 126.2878787 | 130.7680733 | -0.099578221 |
| homeostatic | 9dpa | 135.2482679 | 126.2878787 | 130.7680733 | -0.099578221 |
| homeostatic | 9dpa | 109.5489061 | 102.1082599 | 105.828583 | -0.102324705 |
| homeostatic | 9dpa | 18.71643151 | 28.77361894 | 23.74502522 | 0.618224663 |
| homeostatic | 9dpa | 20.37401437 | 12.18856118 | 16.28128778 | -0.737927118 |
| homeostatic | 9dpa | 68.45303468 | 41.11706077 | 54.78504773 | -0.735769975 |

| | | | | | |
|---|---|---|---|---|---|
| homeostatic | 9dpa | 364.8194699 | 375.6350361 | 370.227253 | 0.041707072 |
| homeostatic | 9dpa | 397.7889339 | 316.7776372 | 357.2832855 | -0.328843557 |
| homeostatic | 9dpa | 51.11285155 | 53.33188947 | 52.22237051 | 0.064064574 |
| homeostatic | 9dpa | 20.73232278 | 25.41775937 | 23.07504107 | 0.290697716 |
| homeostatic | 9dpa | 390.4816924 | 381.7398052 | 386.1107488 | -0.035657349 |
| homeostatic | 9dpa | 124.8703555 | 96.34498378 | 110.6076696 | -0.373316391 |
| homeostatic | 9dpa | 34.45907842 | 32.75896165 | 33.60902003 | -0.07300562 |
| homeostatic | 9dpa | 143.14805 | 135.0825525 | 139.1153012 | -0.081489563 |
| homeostatic | 9dpa | 47.01315238 | 51.27860392 | 49.14587815 | 0.129084842 |
| homeostatic | 9dpa | 329.7613147 | 343.5666173 | 336.663966 | 0.060879132 |
| homeostatic | 9dpa | 27.91352134 | 16.77314287 | 22.34333211 | -0.735138206 |
| homeostatic | 9dpa | 500.8413299 | 520.7481477 | 510.7947388 | 0.057514148 |
| homeostatic | 9dpa | 37.172158 | 56.48998364 | 46.83107082 | 0.604492388 |
| homeostatic | 9dpa | 26.23922001 | 23.92428078 | 25.08175039 | -0.11038063 |
| homeostatic | 9dpa | 86.83034384 | 62.20063639 | 74.51549012 | -0.480704101 |
| homeostatic | 9dpa | 175.4355187 | 179.4438921 | 177.4397054 | 0.033461486 |
| homeostatic | 9dpa | 36.5647897 | 40.05048707 | 38.30763839 | 0.135220624 |
| homeostatic | 9dpa | 39.88673642 | 48.77460653 | 44.33067147 | 0.290014962 |
| homeostatic | 9dpa | 42.18736917 | 32.98104458 | 37.58420687 | -0.353528918 |
| homeostatic | 9dpa | 61.92461768 | 79.3688766 | 70.64674714 | 0.358431808 |
| homeostatic | 9dpa | 50.2153136 | 70.21203426 | 60.21367393 | 0.483357274 |
| homeostatic | 9dpa | 56.80588888 | 53.51184559 | 55.15886723 | -0.085213451 |
| homeostatic | 9dpa | 34.48249748 | 24.64719718 | 29.56484733 | -0.485827563 |
| homeostatic | 9dpa | 9.353924863 | 15.56630341 | 12.46011414 | 0.734038767 |
| homeostatic | 9dpa | 422.298855 | 393.3706879 | 407.8347714 | -0.101931377 |
| homeostatic | 9dpa | 32.0202831 | 33.667742 | 32.84401255 | 0.06476958 |
| homeostatic | 9dpa | 72.10526956 | 78.50678858 | 75.30602907 | 0.125074764 |
| homeostatic | 9dpa | 211.3514231 | 216.2729708 | 213.8121969 | 0.039007364 |
| homeostatic | 9dpa | 61.89276468 | 59.49627739 | 60.69452104 | -0.046392091 |
| homeostatic | 9dpa | 173.4476541 | 168.4975159 | 170.972585 | -0.044733151 |
| homeostatic | 9dpa | 32.52232171 | 30.20180661 | 31.36206416 | -0.101749774 |
| homeostatic | 9dpa | 71.38022809 | 73.71717058 | 72.54869934 | 0.045585984 |
| homeostatic | 9dpa | 473.9415425 | 441.6635616 | 457.8025521 | -0.100795437 |
| homeostatic | 9dpa | 116.6259071 | 96.38208905 | 106.5039981 | -0.273375351 |
| homeostatic | 9dpa | 51.20832921 | 66.00325026 | 58.60578974 | 0.367836071 |
| homeostatic | 9dpa | 1384.784418 | 1397.899482 | 1391.34195 | 0.016138299 |
| homeostatic | 9dpa | 15.85290492 | 20.74456342 | 18.29873417 | 0.392929639 |
| homeostatic | 9dpa | 18719.63318 | 19289.5683 | 19004.60074 | 0.043348334 |
| homeostatic | 9dpa | 62.51423652 | 64.31515847 | 63.41469749 | 0.048777553 |
| homeostatic | 9dpa | 23.38291624 | 25.4915499 | 24.43723307 | 0.110846155 |
| homeostatic | 9dpa | 467.3586477 | 461.8778196 | 464.6182337 | -0.015796801 |
| homeostatic | 9dpa | 43.23555334 | 41.25815572 | 42.24685453 | -0.058688928 |
| homeostatic | 9dpa | 138.4923494 | 132.5630978 | 135.5277236 | -0.06588891 |
| homeostatic | 9dpa | 319.1579942 | 331.2971664 | 325.2275803 | 0.05776076 |
| homeostatic | 9dpa | 189.2149538 | 200.0217879 | 194.6183709 | 0.081433002 |

| | | | | | |
|---|---|---|---|---|---|
| homeostatic | 9dpa | 40.96416508 | 52.71421555 | 46.83919031 | 0.36489509 |
| homeostatic | 9dpa | 1129.370618 | 1109.921111 | 1119.645865 | -0.026525307 |
| homeostatic | 9dpa | 240.4633686 | 234.6551543 | 237.5592614 | -0.031383858 |
| homeostatic | 9dpa | 29.45759266 | 28.46373281 | 28.96066274 | -0.075323841 |
| homeostatic | 9dpa | 24.76345518 | 20.24113628 | 22.50229573 | -0.29486028 |
| homeostatic | 9dpa | 104.9246375 | 129.0956932 | 117.0101654 | 0.298370258 |
| homeostatic | 9dpa | 18.05399198 | 10.85282845 | 14.45341021 | -0.729827161 |
| homeostatic | 9dpa | 3643.375093 | 3603.349282 | 3623.362188 | -0.015839545 |
| homeostatic | 9dpa | 146.3612828 | 129.3850575 | 137.8731702 | -0.175110746 |
| homeostatic | 9dpa | 29.0606728 | 43.99512089 | 36.52789684 | 0.598429559 |
| homeostatic | 9dpa | 33.65063349 | 29.53310068 | 31.59186709 | -0.178410316 |
| homeostatic | 9dpa | 586.8212502 | 577.2149706 | 582.0181104 | -0.026064141 |
| homeostatic | 9dpa | 207.5029107 | 251.1164196 | 229.3096652 | 0.274902176 |
| homeostatic | 9dpa | 37.2602998 | 35.12137826 | 36.19083903 | -0.085185215 |
| homeostatic | 9dpa | 93.10985375 | 97.16548868 | 95.13767121 | 0.062131838 |
| homeostatic | 9dpa | 55.66142277 | 43.35830245 | 49.50986261 | -0.358350933 |
| homeostatic | 9dpa | 112.0637748 | 117.3670809 | 114.7154279 | 0.06413006 |
| homeostatic | 9dpa | 78.93941962 | 52.14258417 | 65.5410019 | -0.597958156 |
| homeostatic | 9dpa | 120.4808444 | 123.2358425 | 121.8583434 | 0.034214695 |
| homeostatic | 9dpa | 155.2679532 | 139.7899063 | 147.5289297 | -0.150714428 |
| homeostatic | 9dpa | 1591.558433 | 1510.658925 | 1551.108679 | -0.075394095 |
| homeostatic | 9dpa | 967.782625 | 984.8901714 | 976.3363982 | 0.025807586 |
| homeostatic | 9dpa | 31.79858791 | 29.77171647 | 30.78515219 | -0.102694319 |
| homeostatic | 9dpa | 115.787748 | 111.6213568 | 113.7045524 | -0.045198613 |
| homeostatic | 9dpa | 131.4420669 | 111.1238433 | 121.2829551 | -0.242125998 |
| homeostatic | 9dpa | 41.64710384 | 37.92231925 | 39.78471155 | -0.12859865 |
| homeostatic | 9dpa | 48.45656329 | 29.33742797 | 38.89699563 | -0.72520241 |
| homeostatic | 9dpa | 88.0171488 | 82.1719809 | 85.09456485 | -0.102722665 |
| homeostatic | 9dpa | 48.6064993 | 35.28147989 | 41.9439896 | -0.462624728 |
| homeostatic | 9dpa | 142.0692984 | 109.3298869 | 125.6995927 | -0.377736241 |
| homeostatic | 9dpa | 97.35870149 | 88.33071215 | 92.84470682 | -0.140647586 |
| homeostatic | 9dpa | 62.67017792 | 58.22879157 | 60.44948475 | -0.112701289 |
| homeostatic | 9dpa | 102.8362768 | 101.0796835 | 101.9579802 | -0.034500236 |
| homeostatic | 9dpa | 46.46026833 | 44.53110404 | 45.49568618 | -0.070880152 |
| homeostatic | 9dpa | 376.5471787 | 403.812717 | 390.1799479 | 0.098861281 |
| homeostatic | 9dpa | 102.7655836 | 108.8454364 | 105.80551 | 0.076858346 |
| homeostatic | 9dpa | 31.35884663 | 25.59186308 | 28.47535486 | -0.290243173 |
| homeostatic | 9dpa | 118.0732116 | 120.1307992 | 119.1020054 | 0.028853882 |
| homeostatic | 9dpa | 118.3293876 | 131.7874752 | 125.0584314 | 0.154650348 |
| homeostatic | 9dpa | 79.55327517 | 61.7272037 | 70.64023943 | -0.365569543 |
| homeostatic | 9dpa | 52.62420779 | 67.41296017 | 60.01858398 | 0.356566978 |
| homeostatic | 9dpa | 187.1005635 | 171.900505 | 179.5005342 | -0.123040254 |
| homeostatic | 9dpa | 39.75818573 | 60.19791243 | 49.97804908 | 0.598589308 |
| homeostatic | 9dpa | 35.15809042 | 58.06365953 | 46.61087498 | 0.723234239 |
| homeostatic | 9dpa | 173.1054015 | 157.6071221 | 165.3562618 | -0.135842534 |

| | | | | | |
|---|---|---|---|---|---|
| homeostatic | 9dpa | 118.1567812 | 124.7906803 | 121.4737307 | 0.071401577 |
| homeostatic | 9dpa | 46.09987371 | 49.11566307 | 47.60776839 | 0.078233512 |
| homeostatic | 9dpa | 129.2998821 | 138.1480905 | 133.7239863 | 0.097715687 |
| homeostatic | 9dpa | 168.811923 | 173.1586119 | 170.9852675 | 0.045602597 |
| homeostatic | 9dpa | 79.45570088 | 101.9554579 | 90.70557937 | 0.360425565 |
| homeostatic | 9dpa | 19.91337259 | 30.18747722 | 25.05042491 | 0.59911086 |
| homeostatic | 9dpa | 1700.680236 | 1635.734224 | 1668.20723 | -0.056182187 |
| homeostatic | 9dpa | 56.8951525 | 51.68749787 | 54.29132518 | -0.138948555 |
| homeostatic | 9dpa | 69.78470778 | 115.0828162 | 92.43376197 | 0.721767635 |
| homeostatic | 9dpa | 151.1958228 | 166.4282243 | 158.8120235 | 0.140674288 |
| homeostatic | 9dpa | 204.1785566 | 183.9392516 | 194.0589041 | -0.150800283 |
| homeostatic | 9dpa | 60.04071474 | 57.55336527 | 58.79704 | -0.061847791 |
| homeostatic | 9dpa | 37.12974963 | 31.53970657 | 34.3347281 | -0.233819066 |
| homeostatic | 9dpa | 54.01864782 | 48.93168891 | 51.47516837 | -0.134092153 |
| homeostatic | 9dpa | 77.27285776 | 64.95400057 | 71.11342917 | -0.252560033 |
| homeostatic | 9dpa | 56.35852884 | 55.008498 | 55.68351342 | -0.047354629 |
| homeostatic | 9dpa | 133.6729718 | 90.07960646 | 111.8762891 | -0.56941112 |
| homeostatic | 9dpa | 41.31316814 | 68.09960328 | 54.70638571 | 0.721180894 |
| homeostatic | 9dpa | 38.04757949 | 36.44270394 | 37.24514172 | -0.063267334 |
| homeostatic | 9dpa | 100.2395016 | 96.40242754 | 98.32096459 | -0.053135589 |
| homeostatic | 9dpa | 38.94797544 | 34.8728721 | 36.91042377 | -0.156095775 |
| homeostatic | 9dpa | 104.2366176 | 86.53624023 | 95.3864289 | -0.269303459 |
| homeostatic | 9dpa | 59.38230661 | 70.62581908 | 65.00406284 | 0.250283892 |
| homeostatic | 9dpa | 31.27729165 | 40.5013083 | 35.88929997 | 0.371004798 |
| homeostatic | 9dpa | 248.4649548 | 268.6860554 | 258.5755051 | 0.11092337 |
| homeostatic | 9dpa | 25.81025203 | 35.6477771 | 30.72901456 | 0.466292168 |
| homeostatic | 9dpa | 18.24753853 | 15.44029536 | 16.84391694 | -0.241415438 |
| homeostatic | 9dpa | 153.3800882 | 140.1109285 | 146.7455084 | -0.129823364 |
| homeostatic | 9dpa | 102.8045899 | 80.40999147 | 91.60729068 | -0.353772782 |
| homeostatic | 9dpa | 140.5651216 | 117.9127478 | 129.2389347 | -0.254095918 |
| homeostatic | 9dpa | 53.48208605 | 35.40766094 | 44.44487349 | -0.593686433 |
| homeostatic | 9dpa | 12.40245462 | 20.47549975 | 16.43897719 | 0.720881678 |
| homeostatic | 9dpa | 27.27135589 | 16.52969256 | 21.90052423 | -0.720258127 |
| homeostatic | 9dpa | 177.2148643 | 173.4146011 | 175.3147327 | -0.036635176 |
| homeostatic | 9dpa | 701.3305141 | 713.7038765 | 707.5171953 | 0.025746854 |
| homeostatic | 9dpa | 61.9781532 | 57.82357939 | 59.9008663 | -0.089092446 |
| homeostatic | 9dpa | 60.51472116 | 63.15430729 | 61.83451422 | 0.054113883 |
| homeostatic | 9dpa | 47.94124459 | 52.38857673 | 50.16491066 | 0.130689025 |
| homeostatic | 9dpa | 29.84491772 | 25.19795186 | 27.52143479 | -0.244419924 |
| homeostatic | 9dpa | 36.21236337 | 32.69478001 | 34.45357169 | -0.140468806 |
| homeostatic | 9dpa | 57.68253666 | 35.0436133 | 46.36307498 | -0.718664859 |
| homeostatic | 9dpa | 47.60184956 | 45.564538 | 46.58319378 | -0.064442979 |
| homeostatic | 9dpa | 32.43912112 | 29.1799882 | 30.80955466 | -0.153008332 |
| homeostatic | 9dpa | 16.01044142 | 26.38275038 | 21.1965959 | 0.719270047 |
| homeostatic | 9dpa | 568.5065028 | 518.3698056 | 543.4381542 | -0.132449967 |

| | | | | | |
|---|---|---|---|---|---|
| homeostatic | 9dpa | 157.642007 | 131.9336463 | 144.7878266 | -0.257347893 |
| homeostatic | 9dpa | 438.9192244 | 431.3511991 | 435.1352118 | -0.02211118 |
| homeostatic | 9dpa | 47.67699727 | 31.71842015 | 39.69770871 | -0.587158052 |
| homeostatic | 9dpa | 32.03466152 | 25.21262738 | 28.62364445 | -0.346829536 |
| homeostatic | 9dpa | 38.85738136 | 49.62818462 | 44.24278299 | 0.353735194 |
| homeostatic | 9dpa | 17.09633906 | 10.35192868 | 13.72413387 | -0.71994469 |
| homeostatic | 9dpa | 486.4650032 | 474.4533339 | 480.4591686 | -0.03439852 |
| homeostatic | 9dpa | 31.46956355 | 34.46762016 | 32.96859186 | 0.130188987 |
| homeostatic | 9dpa | 28.2507407 | 30.29265164 | 29.27169617 | 0.091490883 |
| homeostatic | 9dpa | 1358.213466 | 1335.374515 | 1346.793991 | -0.024600352 |
| homeostatic | 9dpa | 33.31454827 | 36.20838007 | 34.76146417 | 0.124574252 |
| homeostatic | 9dpa | 22.57303188 | 13.69126051 | 18.13214619 | -0.718239103 |
| homeostatic | 9dpa | 18.32517066 | 23.27518916 | 20.80017991 | 0.347642787 |
| homeostatic | 9dpa | 13.35425785 | 21.93129434 | 17.64277609 | 0.717638731 |
| homeostatic | 9dpa | 42.52360735 | 30.68855804 | 36.6060827 | -0.469146667 |
| homeostatic | 9dpa | 1182.801311 | 1200.328748 | 1191.56503 | 0.020486863 |
| homeostatic | 9dpa | 61.11699221 | 66.54479122 | 63.83089172 | 0.117322361 |
| homeostatic | 9dpa | 18.01535426 | 15.28321196 | 16.64928311 | -0.249221215 |
| homeostatic | 9dpa | 417.205437 | 425.1547947 | 421.1801159 | 0.030285721 |
| homeostatic | 9dpa | 37.41413734 | 56.39609123 | 46.90511428 | 0.591114829 |
| homeostatic | 9dpa | 26.38985059 | 39.99226975 | 33.19106017 | 0.599249676 |
| homeostatic | 9dpa | 276.0540619 | 266.6898101 | 271.371936 | -0.04942149 |
| homeostatic | 9dpa | 56.97761794 | 47.28169795 | 52.12965794 | -0.264049975 |
| homeostatic | 9dpa | 30.26837605 | 18.42683301 | 24.34760453 | -0.715784117 |
| homeostatic | 9dpa | 159.3112692 | 167.9912852 | 163.6512772 | 0.07619341 |
| homeostatic | 9dpa | 321.7439869 | 326.952385 | 324.3481859 | 0.024354251 |
| homeostatic | 9dpa | 737.6467595 | 774.4250408 | 756.0359002 | 0.069982949 |
| homeostatic | 9dpa | 332.3130222 | 348.5049258 | 340.408974 | 0.07123403 |
| homeostatic | 9dpa | 12.80030726 | 19.48900099 | 16.14465412 | 0.608111668 |
| homeostatic | 9dpa | 12.80030726 | 19.48900099 | 16.14465412 | 0.608111668 |
| homeostatic | 9dpa | 12.80030726 | 19.48900099 | 16.14465412 | 0.608111668 |
| homeostatic | 9dpa | 12.80030726 | 19.48900099 | 16.14465412 | 0.608111668 |
| homeostatic | 9dpa | 96.61259489 | 69.19826158 | 82.90542823 | -0.480382293 |
| homeostatic | 9dpa | 37.61097487 | 38.71759773 | 38.1642863 | 0.060250911 |
| homeostatic | 9dpa | 398.7246593 | 393.6717195 | 396.1981894 | -0.021275292 |
| homeostatic | 9dpa | 104.0532407 | 97.08837637 | 100.5708085 | -0.104642252 |
| homeostatic | 9dpa | 50.85156846 | 64.9569131 | 57.90424078 | 0.352282732 |
| homeostatic | 9dpa | 502.0568216 | 514.7448609 | 508.4008413 | 0.03527419 |
| homeostatic | 9dpa | 55.79497516 | 67.73447803 | 61.76472659 | 0.279852909 |
| homeostatic | 9dpa | 67.56298281 | 79.81737868 | 73.69018074 | 0.242231277 |
| homeostatic | 9dpa | 39.77975977 | 34.09994053 | 36.93985015 | -0.220020339 |
| homeostatic | 9dpa | 436.9479484 | 461.8730834 | 449.4105159 | 0.07977965 |
| homeostatic | 9dpa | 929.6738466 | 995.9871968 | 962.8305217 | 0.098787219 |
| homeostatic | 9dpa | 51.24313256 | 71.26699145 | 61.25506201 | 0.475239893 |
| homeostatic | 9dpa | 140.5551189 | 171.1006649 | 155.8278919 | 0.283917479 |

| | | | | | |
|---|---|---|---|---|---|
| homeostatic | 9dpa | 1351.418308 | 1381.155455 | 1366.286881 | 0.03234463 |
| homeostatic | 9dpa | 95.17070909 | 89.26719832 | 92.21895371 | -0.092508098 |
| homeostatic | 9dpa | 226.2099494 | 242.693815 | 234.4518822 | 0.103403456 |
| homeostatic | 9dpa | 106.836896 | 115.0605508 | 110.9487234 | 0.105833148 |
| homeostatic | 9dpa | 239.2692504 | 264.9802327 | 252.1247415 | 0.147955816 |
| homeostatic | 9dpa | 89.61105483 | 100.2933572 | 94.95220602 | 0.161403449 |
| homeostatic | 9dpa | 33.27991459 | 24.25653051 | 28.76822255 | -0.458795424 |
| homeostatic | 9dpa | 33.56772703 | 38.81186228 | 36.18979466 | 0.210568511 |
| homeostatic | 9dpa | 92.84755868 | 66.81321256 | 79.83038562 | -0.474472946 |
| homeostatic | 9dpa | 28.22166629 | 35.63936678 | 31.93051654 | 0.337058379 |
| homeostatic | 9dpa | 84.11532767 | 81.02016405 | 82.56774586 | -0.061417994 |
| homeostatic | 9dpa | 61.69470266 | 85.00766294 | 73.3511828 | 0.462024937 |
| homeostatic | 9dpa | 45.93942227 | 35.91585694 | 40.9276396 | -0.355330298 |
| homeostatic | 9dpa | 45.68036088 | 30.38312889 | 38.03174488 | -0.588649187 |
| homeostatic | 9dpa | 112.1982338 | 127.5870631 | 119.8926485 | 0.18345541 |
| homeostatic | 9dpa | 63.36853016 | 81.96569258 | 72.66711137 | 0.37172732 |
| homeostatic | 9dpa | 28.92942527 | 36.47419974 | 32.70181251 | 0.334767269 |
| homeostatic | 9dpa | 141253.1255 | 145557.5391 | 143405.3323 | 0.043311555 |
| homeostatic | 9dpa | 57.46034325 | 68.22007864 | 62.84021094 | 0.249009196 |
| homeostatic | 9dpa | 63.3629468 | 65.80491622 | 64.58393151 | 0.046267092 |
| homeostatic | 9dpa | 51.36797318 | 54.52369127 | 52.94583222 | 0.077513904 |
| homeostatic | 9dpa | 593.0954131 | 609.4554212 | 601.2754171 | 0.040210835 |
| homeostatic | 9dpa | 37.08302001 | 27.03614121 | 32.05958061 | -0.454609026 |
| homeostatic | 9dpa | 13193.22337 | 13658.2588 | 13425.74109 | 0.050001439 |
| homeostatic | 9dpa | 14734.6243 | 14330.15909 | 14532.3917 | -0.040057274 |
| homeostatic | 9dpa | 10.8281119 | 16.62424314 | 13.72617752 | 0.618928699 |
| homeostatic | 9dpa | 44.53520269 | 37.4506319 | 40.9929173 | -0.250454956 |
| homeostatic | 9dpa | 489.3695794 | 768.9909521 | 629.1802657 | 0.652005343 |
| homeostatic | 9dpa | 117.5609594 | 110.0888305 | 113.8248949 | -0.090663809 |
| homeostatic | 9dpa | 341.8634744 | 330.3624886 | 336.1129815 | -0.051677693 |
| homeostatic | 9dpa | 51.48871955 | 40.10622539 | 45.79747247 | -0.361986526 |
| homeostatic | 9dpa | 408.6674723 | 386.7963242 | 397.7318982 | -0.079013645 |
| homeostatic | 9dpa | 42.26499228 | 44.65068126 | 43.45783677 | 0.077607378 |
| homeostatic | 9dpa | 219.8437976 | 233.7885029 | 226.8161503 | 0.090112363 |
| homeostatic | 9dpa | 19.18067105 | 24.26678232 | 21.72372668 | 0.342917219 |
| homeostatic | 9dpa | 211.0770897 | 189.9288199 | 200.5029548 | -0.154319063 |
| homeostatic | 9dpa | 152.5351801 | 158.5860784 | 155.5606292 | 0.060098124 |
| homeostatic | 9dpa | 566.8418884 | 573.1666778 | 570.0042831 | 0.01941116 |
| homeostatic | 9dpa | 46.73692227 | 55.4966053 | 51.11676378 | 0.245548226 |
| homeostatic | 9dpa | 94.45794526 | 86.99183267 | 90.72488896 | -0.122759974 |
| homeostatic | 9dpa | 339.8731831 | 346.7824261 | 343.3278046 | 0.027192895 |
| homeostatic | 9dpa | 78.00626336 | 81.42525866 | 79.71576101 | 0.065283399 |
| homeostatic | 9dpa | 37.85206318 | 52.15462741 | 45.0033453 | 0.463751013 |
| homeostatic | 9dpa | 560.7527281 | 581.1357749 | 570.9442515 | 0.050891561 |
| homeostatic | 9dpa | 46.96029997 | 49.59841149 | 48.27935573 | 0.073799301 |

| | | | | | |
|---|---|---|---|---|---|
| homeostatic | 9dpa | 179.2927228 | 187.4866237 | 183.3896733 | 0.066008493 |
| homeostatic | 9dpa | 91.57872813 | 85.81561508 | 88.69717161 | -0.088163112 |
| homeostatic | 9dpa | 28.43864632 | 17.41909786 | 22.92887209 | -0.709577983 |
| homeostatic | 9dpa | 46.67761689 | 38.93518706 | 42.80640197 | -0.263612272 |
| homeostatic | 9dpa | 899.8553978 | 913.8902455 | 906.8728216 | 0.023272303 |
| homeostatic | 9dpa | 160.1493707 | 165.5789133 | 162.864142 | 0.052037259 |
| homeostatic | 9dpa | 47.53151114 | 44.7487132 | 46.14011217 | -0.089424933 |
| homeostatic | 9dpa | 81.43440706 | 83.43576076 | 82.43508391 | 0.042670009 |
| homeostatic | 9dpa | 47.95495705 | 40.19206193 | 44.07350949 | -0.256299774 |
| homeostatic | 9dpa | 88.37331749 | 95.9130034 | 92.14316045 | 0.11423686 |
| homeostatic | 9dpa | 223.3129577 | 236.2628811 | 229.7879194 | 0.078937897 |
| homeostatic | 9dpa | 864.6442614 | 851.1352186 | 857.88974 | -0.023217456 |
| homeostatic | 9dpa | 89.69311643 | 123.2403182 | 106.4667173 | 0.458561837 |
| homeostatic | 9dpa | 21.25640559 | 23.46420292 | 22.36030426 | 0.130302143 |
| homeostatic | 9dpa | 138.1587204 | 124.6595954 | 131.4091579 | -0.148530339 |
| homeostatic | 9dpa | 24.77340386 | 31.53817108 | 28.15578747 | 0.347929134 |
| homeostatic | 9dpa | 27.05990098 | 44.21263716 | 35.63626907 | 0.707712441 |
| homeostatic | 9dpa | 73.72195236 | 58.24827995 | 65.98511615 | -0.339199889 |
| homeostatic | 9dpa | 41.24975762 | 43.96940115 | 42.60957938 | 0.071702871 |
| homeostatic | 9dpa | 12.24140303 | 19.99044801 | 16.11592552 | 0.708537948 |
| homeostatic | 9dpa | 47.26562445 | 37.42409466 | 42.34485955 | -0.334929076 |
| homeostatic | 9dpa | 38.2287442 | 49.19381765 | 43.71128093 | 0.363050016 |
| homeostatic | 9dpa | 42.28170676 | 37.24746286 | 39.76458481 | -0.179485563 |
| homeostatic | 9dpa | 13.07852096 | 19.79660838 | 16.43756467 | 0.599390942 |
| homeostatic | 9dpa | 39.20945141 | 36.63773674 | 37.92359407 | -0.096893015 |
| homeostatic | 9dpa | 51.05463492 | 47.25203743 | 49.15333618 | -0.123185672 |
| homeostatic | 9dpa | 82.14504966 | 73.87445738 | 78.00975352 | -0.151464152 |
| homeostatic | 9dpa | 112.0879202 | 87.17414706 | 99.63103361 | -0.362921746 |
| homeostatic | 9dpa | 87.84679748 | 82.89152865 | 85.36916307 | -0.080666754 |
| homeostatic | 9dpa | 222.9093957 | 240.2427082 | 231.576052 | 0.107752918 |
| homeostatic | 9dpa | 92.99052125 | 61.96503259 | 77.47777692 | -0.585770794 |
| homeostatic | 9dpa | 461.0311569 | 472.2476736 | 466.6394152 | 0.033985415 |
| homeostatic | 9dpa | 277.6083588 | 267.8190437 | 272.7137013 | -0.052757497 |
| homeostatic | 9dpa | 1412.294377 | 1451.623712 | 1431.959044 | 0.040282016 |
| homeostatic | 9dpa | 6762.563546 | 6560.949509 | 6661.756528 | -0.043519257 |
| homeostatic | 9dpa | 27.39397048 | 23.09590778 | 25.24493913 | -0.245040785 |
| homeostatic | 9dpa | 64.31575504 | 68.22867619 | 66.27221561 | 0.08881322 |
| homeostatic | 9dpa | 164.5819809 | 156.8108478 | 160.6964144 | -0.066484858 |
| homeostatic | 9dpa | 65.70079072 | 60.15017181 | 62.92548127 | -0.124836268 |
| homeostatic | 9dpa | 18.48573961 | 25.35208919 | 21.9189144 | 0.456741908 |
| homeostatic | 9dpa | 26.63110416 | 36.84948585 | 31.740295 | 0.468753312 |
| homeostatic | 9dpa | 28.14657139 | 23.52959455 | 25.83808297 | -0.256346965 |
| homeostatic | 9dpa | 114.7566458 | 121.3629089 | 118.0597774 | 0.076095779 |
| homeostatic | 9dpa | 29.59302672 | 21.45234283 | 25.52268478 | -0.461903625 |
| homeostatic | 9dpa | 204.5485094 | 202.0393659 | 203.2939376 | -0.024153032 |

| | | | | | |
|---|---|---|---|---|---|
| homeostatic | 9dpa | 26.32100612 | 42.89372389 | 34.607365 | 0.704174645 |
| homeostatic | 9dpa | 690.2605135 | 706.9927962 | 698.6266549 | 0.034002465 |
| homeostatic | 9dpa | 108.2798939 | 101.0361893 | 104.6580416 | -0.101845977 |
| homeostatic | 9dpa | 74.4146007 | 49.21348453 | 61.81404262 | -0.597235087 |
| homeostatic | 9dpa | 26.56072628 | 16.30065997 | 21.43069313 | -0.704107721 |
| homeostatic | 9dpa | 52.82864869 | 55.65425624 | 54.24145247 | 0.075838324 |
| homeostatic | 9dpa | 16.55718843 | 10.1583823 | 13.35778536 | -0.704524054 |
| homeostatic | 9dpa | 41.15523586 | 48.01625157 | 44.58574371 | 0.219460667 |
| homeostatic | 9dpa | 18.96768097 | 26.15270848 | 22.56019472 | 0.462376178 |
| homeostatic | 9dpa | 46.24996182 | 28.42292703 | 37.33644442 | -0.702500244 |
| homeostatic | 9dpa | 468.8000273 | 480.8304221 | 474.8152247 | 0.039224859 |
| homeostatic | 9dpa | 40.73888578 | 56.17007667 | 48.45448122 | 0.463058073 |
| homeostatic | 9dpa | 84.3054138 | 60.67951997 | 72.49246688 | -0.474647479 |
| homeostatic | 9dpa | 69.53486366 | 58.63475427 | 64.08480897 | -0.247431088 |
| homeostatic | 9dpa | 936.7571383 | 946.7778576 | 941.7674979 | 0.017179013 |
| homeostatic | 9dpa | 38.33485973 | 62.37694973 | 50.35590473 | 0.701746547 |
| homeostatic | 9dpa | 40.07516907 | 38.08788416 | 39.08152662 | -0.079246831 |
| homeostatic | 9dpa | 28.64717886 | 25.71671768 | 27.18194827 | -0.158171972 |
| homeostatic | 9dpa | 27.41081807 | 22.91644055 | 25.16362931 | -0.264629902 |
| homeostatic | 9dpa | 51.57405685 | 54.46150952 | 53.01778319 | 0.087334806 |
| homeostatic | 9dpa | 934.1185728 | 898.5434133 | 916.330993 | -0.054960316 |
| homeostatic | 9dpa | 272.9073576 | 417.1605143 | 345.0339359 | 0.612029496 |
| homeostatic | 9dpa | 85.36543017 | 79.58399591 | 82.47471304 | -0.098113095 |
| homeostatic | 9dpa | 32.72902591 | 25.6943722 | 29.21169905 | -0.351848679 |
| homeostatic | 9dpa | 16.93674026 | 10.4061697 | 13.67145498 | -0.702864738 |
| homeostatic | 9dpa | 58.47144919 | 65.29433982 | 61.88289451 | 0.159179373 |
| homeostatic | 9dpa | 226.4975773 | 211.3907353 | 218.9441563 | -0.102308144 |
| homeostatic | 9dpa | 114.0035424 | 106.1461855 | 110.074864 | -0.101523842 |
| homeostatic | 9dpa | 67.26976142 | 109.2764861 | 88.27312374 | 0.69979151 |
| homeostatic | 9dpa | 60.93170942 | 44.32674453 | 52.62922698 | -0.459067917 |
| homeostatic | 9dpa | 292.3991872 | 286.8336776 | 289.6164324 | -0.025416285 |
| homeostatic | 9dpa | 73.80021881 | 53.33719785 | 63.56870833 | -0.46786963 |
| homeostatic | 9dpa | 1904.277934 | 1945.421066 | 1924.8495 | 0.031544383 |
| homeostatic | 9dpa | 29.89613789 | 27.90627058 | 28.90120424 | -0.082300321 |
| homeostatic | 9dpa | 76.8776618 | 73.56885493 | 75.22325837 | -0.061944774 |
| homeostatic | 9dpa | 389.8322806 | 406.2302915 | 398.031286 | 0.060642734 |
| homeostatic | 9dpa | 131.4977626 | 125.5285933 | 128.5131779 | -0.070545825 |
| homeostatic | 9dpa | 38.4227565 | 48.83460373 | 43.62868012 | 0.346501182 |
| homeostatic | 9dpa | 39.01760079 | 53.4893069 | 46.25345385 | 0.454755979 |
| homeostatic | 9dpa | 79.43544152 | 71.73802906 | 75.58673529 | -0.15012493 |
| homeostatic | 9dpa | 3156.96579 | 3113.054538 | 3135.010164 | -0.019172347 |
| homeostatic | 9dpa | 22.34548717 | 36.27343899 | 29.30946308 | 0.698783882 |
| homeostatic | 9dpa | 47.84687391 | 34.90085964 | 41.37386678 | -0.455759781 |
| homeostatic | 9dpa | 407.7832648 | 416.3034063 | 412.0433356 | 0.02824863 |
| homeostatic | 9dpa | 60.65655508 | 77.06441571 | 68.8604854 | 0.345609464 |

| | | | | | |
|---|---|---|---|---|---|
| homeostatic | 9dpa | 50.83863245 | 37.14246397 | 43.99054821 | -0.453069305 |
| homeostatic | 9dpa | 4356.104342 | 4229.428432 | 4292.766387 | -0.04274212 |
| homeostatic | 9dpa | 48.12429048 | 61.01222029 | 54.56825538 | 0.344275373 |
| homeostatic | 9dpa | 385.598887 | 378.6210788 | 382.1099829 | -0.03028481 |
| homeostatic | 9dpa | 51.10344174 | 34.1846 | 42.64402087 | -0.579179338 |
| homeostatic | 9dpa | 29.83180476 | 27.3416168 | 28.58671078 | -0.136536601 |
| homeostatic | 9dpa | 146.6354664 | 152.1694209 | 149.4024437 | 0.052110683 |
| homeostatic | 9dpa | 149.5739217 | 134.6695962 | 142.121759 | -0.149963075 |
| homeostatic | 9dpa | 101.4429055 | 112.2856278 | 106.8642667 | 0.146742092 |
| homeostatic | 9dpa | 8348.217352 | 8109.529359 | 8228.873355 | -0.041627272 |
| homeostatic | 9dpa | 42.81534853 | 39.99447816 | 41.40491335 | -0.108567921 |
| homeostatic | 9dpa | 39.17197037 | 37.17985564 | 38.175913 | -0.075704057 |
| homeostatic | 9dpa | 22.1174672 | 14.70151398 | 18.40949059 | -0.589253827 |
| homeostatic | 9dpa | 67.19447319 | 44.86532099 | 56.02989709 | -0.583025531 |
| homeostatic | 9dpa | 40.15335795 | 45.08043372 | 42.61689584 | 0.17410215 |
| homeostatic | 9dpa | 46.56281828 | 36.86227804 | 41.71254816 | -0.337353402 |
| homeostatic | 9dpa | 39.11199256 | 37.47435883 | 38.2931757 | -0.066792968 |
| homeostatic | 9dpa | 8.34346947 | 13.56509842 | 10.95428395 | 0.699356586 |
| homeostatic | 9dpa | 72.7553685 | 64.45481551 | 68.60509201 | -0.180365482 |
| homeostatic | 9dpa | 59.49288461 | 39.67836162 | 49.58562312 | -0.584292648 |
| homeostatic | 9dpa | 104.4865421 | 106.6046289 | 105.5455855 | 0.034530168 |
| homeostatic | 9dpa | 12.07942171 | 15.41029322 | 13.74485746 | 0.348388077 |
| homeostatic | 9dpa | 67.29040826 | 72.51161655 | 69.9010124 | 0.108469248 |
| homeostatic | 9dpa | 186.4596362 | 209.6592867 | 198.0594615 | 0.170853699 |
| homeostatic | 9dpa | 274.7935571 | 266.5687101 | 270.6811336 | -0.044600222 |
| homeostatic | 9dpa | 594.0701467 | 606.9486012 | 600.5093739 | 0.029824297 |
| homeostatic | 9dpa | 19.89304034 | 17.41511391 | 18.65407712 | -0.203937316 |
| homeostatic | 9dpa | 38.97514509 | 42.83590976 | 40.90552742 | 0.13949515 |
| homeostatic | 9dpa | 54.3160864 | 39.38862179 | 46.8523541 | -0.464394791 |
| homeostatic | 9dpa | 31.04070767 | 33.33735184 | 32.18902975 | 0.094066532 |
| homeostatic | 9dpa | 140.5418857 | 138.3073257 | 139.4246057 | -0.025715403 |
| homeostatic | 9dpa | 38.85608433 | 52.82346983 | 45.83977708 | 0.442699704 |
| homeostatic | 9dpa | 34.79782038 | 36.42521828 | 35.61151933 | 0.061602816 |
| homeostatic | 9dpa | 41.53750355 | 49.4187199 | 45.47811173 | 0.250203035 |
| homeostatic | 9dpa | 932.0695445 | 851.7490364 | 891.9092905 | -0.129710731 |
| homeostatic | 9dpa | 23.34776978 | 17.2153718 | 20.28157079 | -0.436392189 |
| homeostatic | 9dpa | 19932.09788 | 20378.19332 | 20155.1456 | 0.031988952 |
| homeostatic | 9dpa | 39.23685643 | 24.23334041 | 31.73509842 | -0.694998654 |
| homeostatic | 9dpa | 9.98403577 | 16.16315798 | 13.07359687 | 0.696644685 |
| homeostatic | 9dpa | 109.3464946 | 91.32432829 | 100.3354115 | -0.260639114 |
| homeostatic | 9dpa | 55.66023443 | 57.50644242 | 56.58333843 | 0.048268695 |
| homeostatic | 9dpa | 58.28318479 | 56.45426908 | 57.36872693 | -0.049552206 |
| homeostatic | 9dpa | 31.75793228 | 43.48175708 | 37.61984468 | 0.452784885 |
| homeostatic | 9dpa | 39.33381574 | 43.36338851 | 41.34860212 | 0.144327689 |
| homeostatic | 9dpa | 43.00858518 | 38.68676509 | 40.84767513 | -0.161410197 |

| | | | | | |
|---|---|---|---|---|---|
| homeostatic | 9dpa | 41.96391539 | 28.25243011 | 35.10817275 | -0.570899364 |
| homeostatic | 9dpa | 29.46085101 | 24.84956115 | 27.15520608 | -0.250483799 |
| homeostatic | 9dpa | 331.4349421 | 355.8420134 | 343.6384778 | 0.102279163 |
| homeostatic | 9dpa | 453.0171368 | 462.0028953 | 457.5100161 | 0.030336977 |
| homeostatic | 9dpa | 44.23585742 | 35.61348916 | 39.92467329 | -0.310600988 |
| homeostatic | 9dpa | 38.85433259 | 35.70327823 | 37.27880541 | -0.112986091 |
| homeostatic | 9dpa | 92.25328463 | 100.8528134 | 96.55304903 | 0.129250189 |
| homeostatic | 9dpa | 76.13055514 | 122.9863631 | 99.55845909 | 0.692008806 |
| homeostatic | 9dpa | 474.053316 | 491.3597833 | 482.7065496 | 0.052686887 |
| homeostatic | 9dpa | 22.47679381 | 25.31236908 | 23.89458145 | 0.174747274 |
| homeostatic | 9dpa | 23.12498091 | 14.29168911 | 18.70833501 | -0.693199725 |
| homeostatic | 9dpa | 186.3817062 | 191.4403301 | 188.9110182 | 0.037664503 |
| homeostatic | 9dpa | 406.8316472 | 401.3091475 | 404.0703974 | -0.019905355 |
| homeostatic | 9dpa | 27.47682306 | 22.09412619 | 24.78547463 | -0.316898348 |
| homeostatic | 9dpa | 9813.323817 | 9700.21435 | 9756.769084 | -0.016874292 |
| homeostatic | 9dpa | 679.986992 | 657.2412518 | 668.6141219 | -0.048506196 |
| homeostatic | 9dpa | 21.56599343 | 32.04324404 | 26.80461873 | 0.571799919 |
| homeostatic | 9dpa | 29.49517873 | 27.51673035 | 28.50595454 | -0.090062562 |
| homeostatic | 9dpa | 362.1548836 | 371.6139441 | 366.8844138 | 0.039659089 |
| homeostatic | 9dpa | 123.762047 | 199.6983073 | 161.7301772 | 0.69013409 |
| homeostatic | 9dpa | 53.91147129 | 79.94702242 | 66.92924685 | 0.568715269 |
| homeostatic | 9dpa | 144.1329829 | 150.8444978 | 147.4887403 | 0.058407151 |
| homeostatic | 9dpa | 51.44658675 | 76.87182947 | 64.15920811 | 0.579149988 |
| homeostatic | 9dpa | 43.64573546 | 39.94411878 | 41.79492712 | -0.136979522 |
| homeostatic | 9dpa | 20.53065476 | 26.5254355 | 23.52804513 | 0.371178042 |
| homeostatic | 9dpa | 25.27157921 | 22.28218966 | 23.77688443 | -0.167194464 |
| homeostatic | 9dpa | 160.9664871 | 174.4159473 | 167.6912172 | 0.113300974 |
| homeostatic | 9dpa | 2206.809072 | 2231.143085 | 2218.976078 | 0.017091536 |
| homeostatic | 9dpa | 34.37657907 | 51.45746832 | 42.91702369 | 0.581393252 |
| homeostatic | 9dpa | 43.939525 | 32.1930857 | 38.06630535 | -0.449050444 |
| homeostatic | 9dpa | 47.90438313 | 61.60669325 | 54.75553819 | 0.363428415 |
| homeostatic | 9dpa | 1173.500871 | 1238.21284 | 1205.856855 | 0.077587716 |
| homeostatic | 9dpa | 45.64345638 | 43.18179446 | 44.41262542 | -0.075523016 |
| homeostatic | 9dpa | 28.85999402 | 17.86542529 | 23.36270966 | -0.689883324 |
| homeostatic | 9dpa | 406.6412464 | 446.6774094 | 426.6593279 | 0.136190914 |
| homeostatic | 9dpa | 29.76340172 | 24.54676656 | 27.15508414 | -0.277107995 |
| homeostatic | 9dpa | 43.45802917 | 41.2202461 | 42.33913764 | -0.083115602 |
| homeostatic | 9dpa | 67.27671271 | 45.13555205 | 56.20613238 | -0.575270873 |
| homeostatic | 9dpa | 51.60897265 | 46.72856796 | 49.16877031 | -0.141940541 |
| homeostatic | 9dpa | 38.44755948 | 42.8986037 | 40.67308159 | 0.155959858 |
| homeostatic | 9dpa | 67.69933628 | 80.634049 | 74.16669264 | 0.253234462 |
| homeostatic | 9dpa | 37.21225003 | 41.24118171 | 39.22671587 | 0.136249999 |
| homeostatic | 9dpa | 40.55660742 | 60.53279126 | 50.54469934 | 0.577398048 |
| homeostatic | 9dpa | 73.53356593 | 82.31946721 | 77.92651657 | 0.164388089 |
| homeostatic | 9dpa | 1010.45642 | 1024.982335 | 1017.719377 | 0.021848602 |

| | | | | | |
|---|---|---|---|---|---|
| homeostatic | 9dpa | 37.40294592 | 39.83440875 | 38.61867733 | 0.092293636 |
| homeostatic | 9dpa | 43.12312429 | 64.05040113 | 53.58676271 | 0.571177944 |
| homeostatic | 9dpa | 43.17063931 | 39.90953419 | 41.54008675 | -0.120682043 |
| homeostatic | 9dpa | 13.35425785 | 20.04410076 | 16.69917931 | 0.587362531 |
| homeostatic | 9dpa | 618.0259685 | 641.3286561 | 629.6773123 | 0.051988976 |
| homeostatic | 9dpa | 26.92615514 | 19.56868251 | 23.24741883 | -0.456894058 |
| homeostatic | 9dpa | 81.70789883 | 77.17512382 | 79.44151132 | -0.080179607 |
| homeostatic | 9dpa | 27.58875577 | 29.96560052 | 28.77717815 | 0.112351786 |
| homeostatic | 9dpa | 191.9546991 | 208.0950455 | 200.0248723 | 0.118714811 |
| homeostatic | 9dpa | 65.68997949 | 44.17715094 | 54.93356522 | -0.572471602 |
| homeostatic | 9dpa | 1618.967911 | 1645.859096 | 1632.413504 | 0.02296355 |
| homeostatic | 9dpa | 35.04474832 | 36.37459878 | 35.70967355 | 0.050271411 |
| homeostatic | 9dpa | 47.79356753 | 43.52846722 | 45.66101738 | -0.134206163 |
| homeostatic | 9dpa | 27.05990098 | 43.57751489 | 35.31870794 | 0.686593289 |
| homeostatic | 9dpa | 82.68534544 | 79.86201633 | 81.27368089 | -0.050337724 |
| homeostatic | 9dpa | 44.06529438 | 34.99684925 | 39.53107181 | -0.331487124 |
| homeostatic | 9dpa | 35.26364841 | 32.59102453 | 33.92733647 | -0.121928595 |
| homeostatic | 9dpa | 31.71387719 | 43.39364045 | 37.55375882 | 0.454193976 |
| homeostatic | 9dpa | 336.0936246 | 319.9956637 | 328.0446441 | -0.06940039 |
| homeostatic | 9dpa | 63.24581795 | 61.123938 | 62.18487798 | -0.059774558 |
| homeostatic | 9dpa | 82.40121357 | 97.38095827 | 89.89108592 | 0.239912981 |
| homeostatic | 9dpa | 45.30104155 | 57.54271089 | 51.42187622 | 0.344859483 |
| homeostatic | 9dpa | 62.7359227 | 49.65276253 | 56.19434261 | -0.336957988 |
| homeostatic | 9dpa | 29.99685274 | 44.84706144 | 37.42195709 | 0.578587103 |
| homeostatic | 9dpa | 22.89448412 | 34.07205154 | 28.48326783 | 0.572911876 |
| homeostatic | 9dpa | 19.38764794 | 12.02159459 | 15.70462127 | -0.686478174 |
| homeostatic | 9dpa | 28.46977538 | 17.72469607 | 23.09723572 | -0.685616297 |
| homeostatic | 9dpa | 62.44627749 | 52.43991964 | 57.44309856 | -0.252526663 |
| homeostatic | 9dpa | 27.14417151 | 43.65515094 | 35.39966122 | 0.684894681 |
| homeostatic | 9dpa | 40.66944058 | 55.65799296 | 48.16371677 | 0.451944799 |
| homeostatic | 9dpa | 361.1732171 | 394.5300603 | 377.8516387 | 0.12666992 |
| homeostatic | 9dpa | 76.21027279 | 82.15640432 | 79.18333855 | 0.108131124 |
| homeostatic | 9dpa | 31.95714449 | 29.72889113 | 30.84301781 | -0.098542264 |
| homeostatic | 9dpa | 9.613756109 | 15.49012302 | 12.55193956 | 0.686463435 |
| homeostatic | 9dpa | 45.19359835 | 57.68682499 | 51.44021167 | 0.352746429 |
| homeostatic | 9dpa | 135.6876665 | 152.6844579 | 144.1860622 | 0.172716168 |
| homeostatic | 9dpa | 89.08187461 | 83.71482119 | 86.3983479 | -0.092214552 |
| homeostatic | 9dpa | 232.6550864 | 258.4285234 | 245.5418049 | 0.149915299 |
| homeostatic | 9dpa | 130.2470797 | 81.09588905 | 105.6714844 | -0.683669019 |
| homeostatic | 9dpa | 89.31164286 | 60.27493954 | 74.7932912 | -0.566313058 |
| homeostatic | 9dpa | 40.5752441 | 55.13095381 | 47.85309896 | 0.442119169 |
| homeostatic | 9dpa | 75.65029043 | 79.97076661 | 77.81052852 | 0.074148512 |
| homeostatic | 9dpa | 35.16799318 | 39.79651283 | 37.48225301 | 0.186104266 |
| homeostatic | 9dpa | 27.91510672 | 41.57048607 | 34.7427964 | 0.573822413 |
| homeostatic | 9dpa | 29.56676601 | 43.7062261 | 36.63649606 | 0.564547496 |

| | | | | | |
|---|---|---|---|---|---|
| homeostatic | 9dpa | 30.21054987 | 26.71351015 | 28.46203001 | -0.180949031 |
| homeostatic | 9dpa | 132.2635261 | 137.2075083 | 134.7355172 | 0.044774764 |
| homeostatic | 9dpa | 121.1710155 | 94.39369321 | 107.7823544 | -0.361323425 |
| homeostatic | 9dpa | 28.04726713 | 23.62066252 | 25.83396482 | -0.249077277 |
| homeostatic | 9dpa | 40.59356609 | 54.98101623 | 47.78729116 | 0.438270339 |
| homeostatic | 9dpa | 2893.452256 | 2996.280396 | 2944.866326 | 0.050201005 |
| homeostatic | 9dpa | 68.29451325 | 72.69547425 | 70.49499375 | 0.089870963 |
| homeostatic | 9dpa | 46.48856167 | 36.82407674 | 41.65631921 | -0.338467607 |
| homeostatic | 9dpa | 156.3675023 | 149.2718695 | 152.8196859 | -0.070269439 |
| homeostatic | 9dpa | 68.59962349 | 71.14311366 | 69.87136858 | 0.054004229 |
| homeostatic | 9dpa | 216.8278634 | 210.7751171 | 213.8014903 | -0.040973586 |
| homeostatic | 9dpa | 19.95900571 | 22.30532604 | 21.13216587 | 0.142838542 |
| homeostatic | 9dpa | 37.56160953 | 47.20299019 | 42.38229986 | 0.329506416 |
| homeostatic | 9dpa | 173.6138538 | 182.8365907 | 178.2252223 | 0.077490426 |
| homeostatic | 9dpa | 51.16460269 | 55.1146117 | 53.13960719 | 0.104518778 |
| homeostatic | 9dpa | 248.1327801 | 259.718797 | 253.9257886 | 0.065008706 |
| homeostatic | 9dpa | 46.21047113 | 44.35609617 | 45.28328365 | -0.057543362 |
| homeostatic | 9dpa | 105.3491635 | 65.70382105 | 85.52649228 | -0.680895214 |
| homeostatic | 9dpa | 25.99372144 | 24.05009715 | 25.02190929 | -0.109180221 |
| homeostatic | 9dpa | 33.85452688 | 24.61638997 | 29.23545843 | -0.461785388 |
| homeostatic | 9dpa | 34.07006154 | 35.72747168 | 34.89876661 | 0.086808142 |
| homeostatic | 9dpa | 313.9616387 | 320.6844981 | 317.3230684 | 0.026302884 |
| homeostatic | 9dpa | 34.37900379 | 25.35965125 | 29.86932752 | -0.438677117 |
| homeostatic | 9dpa | 40.57874955 | 27.46363508 | 34.02119231 | -0.561790747 |
| homeostatic | 9dpa | 148.2487909 | 124.2423902 | 136.2455906 | -0.254307524 |
| homeostatic | 9dpa | 29.74399959 | 37.22453218 | 33.48426589 | 0.325730094 |
| homeostatic | 9dpa | 219.0091104 | 212.935606 | 215.9723582 | -0.03985721 |
| homeostatic | 9dpa | 708.9162836 | 721.6884249 | 715.3023542 | 0.023642544 |
| homeostatic | 9dpa | 44.40022471 | 42.82701522 | 43.61361996 | -0.058925329 |
| homeostatic | 9dpa | 14.18889896 | 21.31825673 | 17.75357785 | 0.588053393 |
| homeostatic | 9dpa | 46.17112123 | 33.91052902 | 40.04082512 | -0.447449267 |
| homeostatic | 9dpa | 58.95904826 | 39.74298334 | 49.3510158 | -0.56952749 |
| homeostatic | 9dpa | 72.57941634 | 61.43046019 | 67.00493827 | -0.242261196 |
| homeostatic | 9dpa | 48.05446201 | 51.40695261 | 49.73070731 | 0.088722455 |
| homeostatic | 9dpa | 71.09518135 | 75.5760869 | 73.33563413 | 0.083011279 |
| homeostatic | 9dpa | 3134.089678 | 3082.154079 | 3108.121879 | -0.023920349 |
| homeostatic | 9dpa | 12.21206857 | 19.58859883 | 15.9003337 | 0.680391758 |
| homeostatic | 9dpa | 515.8403983 | 502.8084419 | 509.3244201 | -0.036973821 |
| homeostatic | 9dpa | 118.3880798 | 100.5985293 | 109.4933046 | -0.234462727 |
| homeostatic | 9dpa | 170.7270703 | 180.1869334 | 175.4570018 | 0.076032861 |
| homeostatic | 9dpa | 18.77642592 | 27.77342747 | 23.27492669 | 0.565744624 |
| homeostatic | 9dpa | 15.2686482 | 10.08474087 | 12.67669453 | -0.602672131 |
| homeostatic | 9dpa | 57.63749417 | 53.94685751 | 55.79217584 | -0.09330952 |
| homeostatic | 9dpa | 18.61432798 | 22.41214061 | 20.5132343 | 0.267632894 |
| homeostatic | 9dpa | 125.4984919 | 200.7632164 | 163.1308542 | 0.677838895 |

| | | | | | |
|---|---|---|---|---|---|
| homeostatic | 9dpa | 95.09399574 | 98.88730801 | 96.99065187 | 0.057429703 |
| homeostatic | 9dpa | 192.0807707 | 196.8892333 | 194.485002 | 0.028618339 |
| homeostatic | 9dpa | 355.9986922 | 383.4111261 | 369.7049092 | 0.106689578 |
| homeostatic | 9dpa | 33.10743091 | 48.75054529 | 40.9289881 | 0.558895867 |
| homeostatic | 9dpa | 43.17691188 | 39.12372018 | 41.15031603 | -0.148500847 |
| homeostatic | 9dpa | 45.52096573 | 33.59964095 | 39.56030334 | -0.43973893 |
| homeostatic | 9dpa | 200.9946703 | 250.4710114 | 225.7328409 | 0.317393062 |
| homeostatic | 9dpa | 455.4644339 | 447.3078492 | 451.3861416 | -0.02466731 |
| homeostatic | 9dpa | 23.12714154 | 19.89496186 | 21.5110517 | -0.216200646 |
| homeostatic | 9dpa | 56.66410847 | 67.27294606 | 61.96852726 | 0.247819365 |
| homeostatic | 9dpa | 22.35401969 | 25.07153558 | 23.71277763 | 0.180378768 |
| homeostatic | 9dpa | 289.7776692 | 237.5487902 | 263.6632297 | -0.287067353 |
| homeostatic | 9dpa | 14.02429617 | 18.04826724 | 16.03628171 | 0.359880288 |
| homeostatic | 9dpa | 39.18722293 | 37.61802454 | 38.40262374 | -0.051094581 |
| homeostatic | 9dpa | 128.382947 | 120.75166 | 124.5673035 | -0.088701867 |
| homeostatic | 9dpa | 142.8649538 | 130.6282494 | 136.7466016 | -0.130443297 |
| homeostatic | 9dpa | 16.42266636 | 18.40745324 | 17.4150598 | 0.172231269 |
| homeostatic | 9dpa | 89.53544511 | 81.94522259 | 85.74033385 | -0.129763501 |
| homeostatic | 9dpa | 44.31881108 | 35.51813933 | 39.91847521 | -0.317659457 |
| homeostatic | 9dpa | 61.78677391 | 98.70529381 | 80.24603386 | 0.675526545 |
| homeostatic | 9dpa | 66.06762151 | 84.25751681 | 75.16256916 | 0.350279883 |
| homeostatic | 9dpa | 30.63511782 | 45.47977261 | 38.05744522 | 0.56963422 |
| homeostatic | 9dpa | 69.27124002 | 74.49489918 | 71.8830696 | 0.105605779 |
| homeostatic | 9dpa | 83.64079004 | 92.99857929 | 88.31968466 | 0.152077858 |
| homeostatic | 9dpa | 30.98214151 | 36.28804789 | 33.6350947 | 0.2257433 |
| homeostatic | 9dpa | 265.8201451 | 277.3563357 | 271.5882404 | 0.060593448 |
| homeostatic | 9dpa | 16.2464883 | 20.51147997 | 18.37898413 | 0.332391458 |
| homeostatic | 9dpa | 346.7318903 | 340.1010499 | 343.4164701 | -0.029179266 |
| homeostatic | 9dpa | 43.37079112 | 27.16776662 | 35.26927887 | -0.674964555 |
| homeostatic | 9dpa | 28.37448634 | 32.99278874 | 30.68363754 | 0.220958454 |
| homeostatic | 9dpa | 53.05059797 | 48.08848549 | 50.56954173 | -0.142126531 |
| homeostatic | 9dpa | 66.54758029 | 69.43720741 | 67.99239385 | 0.054756386 |
| homeostatic | 9dpa | 17.81443481 | 28.45249305 | 23.13346393 | 0.674752143 |
| homeostatic | 9dpa | 56.23278896 | 59.01082591 | 57.62180744 | 0.072741717 |
| homeostatic | 9dpa | 104.2216213 | 107.0377467 | 105.629684 | 0.043931476 |
| homeostatic | 9dpa | 2061.194218 | 2100.226364 | 2080.710291 | 0.027720062 |
| homeostatic | 9dpa | 25.89344743 | 38.24637053 | 32.06990898 | 0.561460523 |
| homeostatic | 9dpa | 54.29345145 | 56.29027432 | 55.29186288 | 0.051682006 |
| homeostatic | 9dpa | 72.33988354 | 66.56423023 | 69.45205689 | -0.12654251 |
| homeostatic | 9dpa | 37.85499179 | 25.74848083 | 31.80173631 | -0.555617833 |
| homeostatic | 9dpa | 1857.270298 | 1953.884075 | 1905.577187 | 0.072941122 |
| homeostatic | 9dpa | 187.8462488 | 197.2434449 | 192.5448468 | 0.070944109 |
| homeostatic | 9dpa | 100.3239425 | 97.57488097 | 98.94941173 | -0.03574778 |
| homeostatic | 9dpa | 1544.905336 | 1603.413371 | 1574.159354 | 0.053040432 |
| homeostatic | 9dpa | 13.9836432 | 10.62589247 | 12.30476784 | -0.384618782 |

| | | | | | |
|---|---|---|---|---|---|
| homeostatic | 9dpa | 24.51499616 | 36.08019574 | 30.29759595 | 0.556888179 |
| homeostatic | 9dpa | 61.52791495 | 58.98079983 | 60.25435739 | -0.066747601 |
| homeostatic | 9dpa | 61.56127474 | 90.60100929 | 76.08114202 | 0.556914256 |
| homeostatic | 9dpa | 79.55144263 | 66.98085779 | 73.26615021 | -0.249078519 |
| homeostatic | 9dpa | 221.9519503 | 215.190818 | 218.5713842 | -0.048560923 |
| homeostatic | 9dpa | 331.0386413 | 322.0586192 | 326.5486303 | -0.039798557 |
| homeostatic | 9dpa | 78.46635832 | 91.91006727 | 85.1882128 | 0.228838756 |
| homeostatic | 9dpa | 64.93557273 | 62.41918478 | 63.67737875 | -0.058372916 |
| homeostatic | 9dpa | 113.5466659 | 109.5929989 | 111.5698324 | -0.054006294 |
| homeostatic | 9dpa | 24.7917065 | 15.58550861 | 20.18860755 | -0.671991428 |
| homeostatic | 9dpa | 15.4962414 | 22.85312023 | 19.17468082 | 0.559404441 |
| homeostatic | 9dpa | 38.52997782 | 33.0219484 | 35.77596311 | -0.222561572 |
| homeostatic | 9dpa | 23.15038969 | 28.96838625 | 26.05938797 | 0.324583758 |
| homeostatic | 9dpa | 239.2749019 | 256.1062867 | 247.6905943 | 0.098339866 |
| homeostatic | 9dpa | 26.88717451 | 28.42570845 | 27.65644148 | 0.09628369 |
| homeostatic | 9dpa | 23.16960473 | 17.15896992 | 20.16428732 | -0.435969482 |
| homeostatic | 9dpa | 23.16960473 | 17.15896992 | 20.16428732 | -0.435969482 |
| homeostatic | 9dpa | 23.16960473 | 17.15896992 | 20.16428732 | -0.435969482 |
| homeostatic | 9dpa | 61.45454795 | 66.48496469 | 63.96975632 | 0.104320417 |
| homeostatic | 9dpa | 7581.103408 | 7687.139545 | 7634.121476 | 0.020190878 |
| homeostatic | 9dpa | 88.39162459 | 80.66864636 | 84.53013547 | -0.134252655 |
| homeostatic | 9dpa | 30.75406678 | 27.89632573 | 29.32519626 | -0.146306078 |
| homeostatic | 9dpa | 61.8222606 | 59.43543197 | 60.62884629 | -0.060205318 |
| homeostatic | 9dpa | 36.79555597 | 38.95066747 | 37.87311172 | 0.072888524 |
| homeostatic | 9dpa | 24.96008943 | 15.68161491 | 20.32085217 | -0.67033769 |
| homeostatic | 9dpa | 20.27063489 | 22.35557209 | 21.31310349 | 0.141365272 |
| homeostatic | 9dpa | 35.35913168 | 22.20655667 | 28.78284418 | -0.669457795 |
| homeostatic | 9dpa | 152.8795126 | 162.7003046 | 157.7899086 | 0.090432548 |
| homeostatic | 9dpa | 30.3052045 | 38.02981622 | 34.16751036 | 0.326104035 |
| homeostatic | 9dpa | 92.92137818 | 97.71968684 | 95.32053251 | 0.069148788 |
| homeostatic | 9dpa | 46.28806234 | 39.45144816 | 42.86975525 | -0.230408279 |
| homeostatic | 9dpa | 469.2834201 | 475.9914844 | 472.6374523 | 0.02124434 |
| homeostatic | 9dpa | 38.92980593 | 37.31486021 | 38.12233307 | -0.068835905 |
| homeostatic | 9dpa | 28.77924755 | 22.7537118 | 25.76647967 | -0.342677052 |
| homeostatic | 9dpa | 47.63112306 | 32.540812 | 40.08596753 | -0.548418849 |
| homeostatic | 9dpa | 237.7680611 | 224.3418223 | 231.0549417 | -0.085987071 |
| homeostatic | 9dpa | 36.41345838 | 22.91542054 | 29.66443946 | -0.667775148 |
| homeostatic | 9dpa | 32.79755959 | 48.0144573 | 40.40600845 | 0.550978065 |
| homeostatic | 9dpa | 41.13139746 | 32.29802446 | 36.71471096 | -0.351855511 |
| homeostatic | 9dpa | 66.44672144 | 83.01188882 | 74.72930513 | 0.32195515 |
| homeostatic | 9dpa | 36.6790454 | 38.49119758 | 37.58512149 | 0.073559634 |
| homeostatic | 9dpa | 88.23932198 | 92.47419753 | 90.35675975 | 0.059303454 |
| homeostatic | 9dpa | 60.92791037 | 72.03653469 | 66.48222253 | 0.24201676 |
| homeostatic | 9dpa | 89.40597411 | 128.6717707 | 109.0388724 | 0.525336803 |
| homeostatic | 9dpa | 104.5776112 | 97.88549351 | 101.2315524 | -0.100061253 |

| | | | | | |
|---|---|---|---|---|---|
| homeostatic | 9dpa | 23.13856869 | 31.13771052 | 27.1381396 | 0.427228573 |
| homeostatic | 9dpa | 36.60543915 | 24.93016655 | 30.76780285 | -0.554025023 |
| homeostatic | 9dpa | 88.84062434 | 93.29825954 | 91.06944194 | 0.072900353 |
| homeostatic | 9dpa | 19.0521628 | 27.93148763 | 23.49182522 | 0.553375137 |
| homeostatic | 9dpa | 67.85121218 | 57.74474066 | 62.79797642 | -0.231357278 |
| homeostatic | 9dpa | 112.9397054 | 122.2645743 | 117.6021398 | 0.113507457 |
| homeostatic | 9dpa | 20.05508665 | 23.50209813 | 21.77859239 | 0.231032958 |
| homeostatic | 9dpa | 527.2907196 | 514.2807561 | 520.7857378 | -0.03785608 |
| homeostatic | 9dpa | 107.495349 | 103.349391 | 105.42237 | -0.050377181 |
| homeostatic | 9dpa | 75.50137615 | 72.42574024 | 73.9635582 | -0.058001835 |
| homeostatic | 9dpa | 22.2983381 | 14.02519369 | 18.1617659 | -0.666105734 |
| homeostatic | 9dpa | 442.5749053 | 437.2496773 | 439.9122913 | -0.015135115 |
| homeostatic | 9dpa | 21.1275334 | 33.50279026 | 27.31516183 | 0.665380485 |
| homeostatic | 9dpa | 15.84970602 | 25.15791432 | 20.50381017 | 0.665778612 |
| homeostatic | 9dpa | 1050.499076 | 1036.236712 | 1043.367894 | -0.021418635 |
| homeostatic | 9dpa | 52.85337259 | 50.63975687 | 51.74656473 | -0.048058278 |
| homeostatic | 9dpa | 288.8096024 | 295.7956258 | 292.3026141 | 0.036073868 |
| homeostatic | 9dpa | 34.4168094 | 43.67068982 | 39.04374961 | 0.343856121 |
| homeostatic | 9dpa | 60.28050761 | 47.72619992 | 54.00335377 | -0.337345527 |
| homeostatic | 9dpa | 52.16943171 | 35.74159412 | 43.95551292 | -0.5445173 |
| homeostatic | 9dpa | 44.40936607 | 36.96599022 | 40.68767815 | -0.266124404 |
| homeostatic | 9dpa | 22467.06335 | 23124.78491 | 22795.92413 | 0.041662179 |
| homeostatic | 9dpa | 122.5104934 | 118.5797883 | 120.5451409 | -0.042972064 |
| homeostatic | 9dpa | 48.20123457 | 33.0132949 | 40.60726474 | -0.544879144 |
| homeostatic | 9dpa | 48.68782467 | 40.86236274 | 44.77509371 | -0.248910208 |
| homeostatic | 9dpa | 30.58614647 | 20.813134 | 25.69964023 | -0.556178292 |
| homeostatic | 9dpa | 23.48974228 | 27.70396716 | 25.59685472 | 0.234707297 |
| homeostatic | 9dpa | 32.74959688 | 47.7342702 | 40.24193354 | 0.544288893 |
| homeostatic | 9dpa | 176.5582501 | 167.9242206 | 172.2412354 | -0.074857471 |
| homeostatic | 9dpa | 152.7399948 | 155.4931691 | 154.116582 | 0.027929584 |
| homeostatic | 9dpa | 33.3286461 | 28.07968837 | 30.70416724 | -0.247918618 |
| homeostatic | 9dpa | 138.5388024 | 165.9928557 | 152.2658291 | 0.260336281 |
| homeostatic | 9dpa | 26.45831114 | 35.61747351 | 31.03789233 | 0.428821806 |
| homeostatic | 9dpa | 241.6994367 | 253.2832014 | 247.491319 | 0.068891004 |
| homeostatic | 9dpa | 189.2347514 | 172.0524791 | 180.6436153 | -0.135542277 |
| homeostatic | 9dpa | 70.43298501 | 64.70782033 | 67.57040267 | -0.130198559 |
| homeostatic | 9dpa | 185.8972975 | 180.8001408 | 183.3487191 | -0.039200465 |
| homeostatic | 9dpa | 34.34315263 | 29.13126504 | 31.73720884 | -0.237041542 |
| homeostatic | 9dpa | 26.56615621 | 16.77314287 | 21.66964954 | -0.663088951 |
| homeostatic | 9dpa | 20.74478114 | 30.28853035 | 25.51665574 | 0.547484564 |
| homeostatic | 9dpa | 55.35763451 | 60.52964529 | 57.9436399 | 0.125057902 |
| homeostatic | 9dpa | 2820.714993 | 2852.114773 | 2836.414883 | 0.016713821 |
| homeostatic | 9dpa | 258.2659069 | 245.9388854 | 252.1023962 | -0.068981016 |
| homeostatic | 9dpa | 126.7685134 | 131.9511879 | 129.3598507 | 0.052777253 |
| homeostatic | 9dpa | 250.4431792 | 241.1803072 | 245.8117432 | -0.05623598 |

| | | | | | |
|---|---|---|---|---|---|
| homeostatic | 9dpa | 8.346411154 | 13.20463893 | 10.77552504 | 0.663742163 |
| homeostatic | 9dpa | 2839.953272 | 2796.886905 | 2818.420089 | -0.021330172 |
| homeostatic | 9dpa | 621.1663788 | 392.9992956 | 507.0828372 | -0.660405597 |
| homeostatic | 9dpa | 21.65086247 | 31.76046948 | 26.70566598 | 0.551375267 |
| homeostatic | 9dpa | 51.31242482 | 48.15031561 | 49.73137022 | -0.099659136 |
| homeostatic | 9dpa | 54.41269041 | 37.16754352 | 45.79011697 | -0.55034232 |
| homeostatic | 9dpa | 15.8349179 | 23.43304039 | 19.63397915 | 0.564457175 |
| homeostatic | 9dpa | 79.32910299 | 62.77583436 | 71.05246867 | -0.33795123 |
| homeostatic | 9dpa | 188.5822886 | 181.0605606 | 184.8214246 | -0.059708641 |
| homeostatic | 9dpa | 61.54927783 | 57.92807099 | 59.73867441 | -0.082638378 |
| homeostatic | 9dpa | 49.14294134 | 43.86670556 | 46.50482345 | -0.157312493 |
| homeostatic | 9dpa | 180.6765286 | 186.9683732 | 183.8224509 | 0.045075526 |
| homeostatic | 9dpa | 1242.534247 | 1182.644374 | 1212.589311 | -0.071153838 |
| homeostatic | 9dpa | 115.2469089 | 118.0453683 | 116.6461386 | 0.028777787 |
| homeostatic | 9dpa | 572.2754232 | 593.2067419 | 582.7410826 | 0.05331107 |
| homeostatic | 9dpa | 30.32260055 | 28.26628267 | 29.29444161 | -0.107198276 |
| homeostatic | 9dpa | 49.1354318 | 39.09153098 | 44.11348139 | -0.331643288 |
| homeostatic | 9dpa | 102.0585732 | 112.3004923 | 107.1795327 | 0.134524432 |
| homeostatic | 9dpa | 320.0002607 | 345.1178608 | 332.5590608 | 0.109161405 |
| homeostatic | 9dpa | 35.33314055 | 22.38231062 | 28.85772559 | -0.659245648 |
| homeostatic | 9dpa | 41.28852862 | 44.03839706 | 42.66346284 | 0.08892628 |
| homeostatic | 9dpa | 28.20792128 | 41.1623977 | 34.68515949 | 0.544999839 |
| homeostatic | 9dpa | 63.06953906 | 92.00354142 | 77.53654024 | 0.544775785 |
| homeostatic | 9dpa | 51.82630833 | 41.32479611 | 46.57555222 | -0.324143378 |
| homeostatic | 9dpa | 43.80997365 | 40.82176801 | 42.31587083 | -0.093428071 |
| homeostatic | 9dpa | 51.37399618 | 55.21029307 | 53.29214463 | 0.097689639 |
| homeostatic | 9dpa | 28.74648095 | 26.8606268 | 27.80355388 | -0.090842382 |
| homeostatic | 9dpa | 379.5516543 | 363.7729387 | 371.6622965 | -0.061598137 |
| homeostatic | 9dpa | 168.968685 | 153.6632586 | 161.3159718 | -0.134007969 |
| homeostatic | 9dpa | 146.9584903 | 178.6351246 | 162.7968075 | 0.281010538 |
| homeostatic | 9dpa | 28.94739563 | 26.86045041 | 27.90392302 | -0.096518525 |
| homeostatic | 9dpa | 30.44238861 | 48.02431237 | 39.23335049 | 0.657593197 |
| homeostatic | 9dpa | 884.0598231 | 875.5791278 | 879.8194754 | -0.015367952 |
| homeostatic | 9dpa | 160.5399946 | 153.2223331 | 156.8811638 | -0.06457565 |
| homeostatic | 9dpa | 117.9035015 | 113.7216963 | 115.8125989 | -0.051788956 |
| homeostatic | 9dpa | 365.9476631 | 387.4861953 | 376.7169292 | 0.082085784 |
| homeostatic | 9dpa | 22.96936125 | 20.29448443 | 21.63192284 | -0.165361612 |
| homeostatic | 9dpa | 186.4887465 | 174.7094832 | 180.5991148 | -0.096234 |
| homeostatic | 9dpa | 38.86553867 | 35.52226133 | 37.1939 | -0.125631145 |
| homeostatic | 9dpa | 72.56291532 | 74.68842562 | 73.62567047 | 0.037827929 |
| homeostatic | 9dpa | 55.70836733 | 52.81681606 | 54.2625917 | -0.070450183 |
| homeostatic | 9dpa | 78.38203353 | 58.04462887 | 68.2133312 | -0.433387353 |
| homeostatic | 9dpa | 13.6215988 | 10.01182014 | 11.81670947 | -0.446054089 |
| homeostatic | 9dpa | 52.09546055 | 38.85053478 | 45.47299767 | -0.422599836 |
| homeostatic | 9dpa | 63.43936234 | 47.03311682 | 55.23623958 | -0.429768561 |

| | | | | | |
|---|---|---|---|---|---|
| homeostatic | 9dpa | 2059.471066 | 2101.193861 | 2080.332464 | 0.029963448 |
| homeostatic | 9dpa | 35.85671197 | 56.48277478 | 46.16974338 | 0.656058271 |
| homeostatic | 9dpa | 237.4577289 | 202.3691024 | 219.9134156 | -0.230449292 |
| homeostatic | 9dpa | 31.27451716 | 37.3099182 | 34.29221768 | 0.249372255 |
| homeostatic | 9dpa | 335.780256 | 314.4077407 | 325.0939984 | -0.094278886 |
| homeostatic | 9dpa | 37.78524098 | 41.86272767 | 39.82398432 | 0.139778615 |
| homeostatic | 9dpa | 53.62347046 | 49.14666109 | 51.38506578 | -0.128363516 |
| homeostatic | 9dpa | 173.7976078 | 170.3829763 | 172.090292 | -0.03141783 |
| homeostatic | 9dpa | 10.2613701 | 16.16315798 | 13.21226404 | 0.65708974 |
| homeostatic | 9dpa | 172.7363069 | 168.7072142 | 170.7217606 | -0.037967267 |
| homeostatic | 9dpa | 314.5095795 | 336.9726135 | 325.7410965 | 0.098625642 |
| homeostatic | 9dpa | 16.09746411 | 10.82048323 | 13.45897367 | -0.574412368 |
| homeostatic | 9dpa | 137.9948274 | 131.6837817 | 134.8393045 | -0.070393469 |
| homeostatic | 9dpa | 23.77416745 | 25.80126868 | 24.78771806 | 0.105282837 |
| homeostatic | 9dpa | 15.04524305 | 9.517095717 | 12.28116939 | -0.65693608 |
| homeostatic | 9dpa | 102.7662203 | 112.3301638 | 107.5481921 | 0.12814721 |
| homeostatic | 9dpa | 291.0413333 | 284.838847 | 287.9400902 | -0.036892403 |
| homeostatic | 9dpa | 222.3346187 | 218.3546136 | 220.3446162 | -0.02123479 |
| homeostatic | 9dpa | 23.9158261 | 16.21192132 | 20.06387371 | -0.55967001 |
| homeostatic | 9dpa | 249.037948 | 233.9937406 | 241.5158443 | -0.092585758 |
| homeostatic | 9dpa | 119.7936789 | 133.0420152 | 126.417847 | 0.148943447 |
| homeostatic | 9dpa | 106.4712144 | 101.4333231 | 103.9522688 | -0.066455 |
| homeostatic | 9dpa | 276.6756695 | 285.6829563 | 281.1793129 | 0.040800322 |
| homeostatic | 9dpa | 129.7352264 | 125.5368866 | 127.6360565 | -0.045153765 |
| homeostatic | 9dpa | 25.28666893 | 16.02879279 | 20.65773086 | -0.654697497 |
| homeostatic | 9dpa | 29.21154799 | 19.97871055 | 24.59512927 | -0.549310625 |
| homeostatic | 9dpa | 100.1176448 | 90.1368422 | 95.1272435 | -0.151159304 |
| homeostatic | 9dpa | 503.0352977 | 474.7248406 | 488.8800692 | -0.084734303 |
| homeostatic | 9dpa | 115.1231162 | 106.033956 | 110.5785361 | -0.120235143 |
| homeostatic | 9dpa | 34.91008112 | 38.73016585 | 36.82012349 | 0.158911207 |
| homeostatic | 9dpa | 55.08086306 | 44.15485434 | 49.6178587 | -0.318406141 |
| homeostatic | 9dpa | 19.13606856 | 12.15556075 | 15.64581465 | -0.654542411 |
| homeostatic | 9dpa | 58.17143258 | 78.63055115 | 68.40099187 | 0.434315676 |
| homeostatic | 9dpa | 26.87567477 | 17.11349965 | 21.99458721 | -0.653498324 |
| homeostatic | 9dpa | 15.50967022 | 22.60453247 | 19.05710135 | 0.543983908 |
| homeostatic | 9dpa | 295.057994 | 304.3068133 | 299.6824036 | 0.044916803 |
| homeostatic | 9dpa | 24.8790076 | 27.54822373 | 26.21361566 | 0.146755059 |
| homeostatic | 9dpa | 15.3050743 | 22.46445657 | 18.88476544 | 0.551613311 |
| homeostatic | 9dpa | 123.6529294 | 132.1098738 | 127.8814016 | 0.091719007 |
| homeostatic | 9dpa | 37.30191858 | 43.41163296 | 40.35677577 | 0.219299196 |
| homeostatic | 9dpa | 200.8558248 | 267.2901988 | 234.0730118 | 0.412442442 |
| homeostatic | 9dpa | 57.12734924 | 55.87200402 | 56.49967663 | -0.045414343 |
| homeostatic | 9dpa | 24.74343702 | 32.92540359 | 28.8344203 | 0.413182971 |
| homeostatic | 9dpa | 359.2990399 | 347.4343459 | 353.3666929 | -0.044944918 |
| homeostatic | 9dpa | 39.18319941 | 36.72301185 | 37.95310563 | -0.104165977 |

| | | | | | |
|---|---|---|---|---|---|
| homeostatic | 9dpa | 29.85289559 | 35.17993878 | 32.51641718 | 0.238525538 |
| homeostatic | 9dpa | 39.8870054 | 47.55959875 | 43.72330208 | 0.253854491 |
| homeostatic | 9dpa | 43.04846533 | 38.39344048 | 40.7209529 | -0.16622086 |
| homeostatic | 9dpa | 53.06815245 | 71.78325501 | 62.42570373 | 0.435433629 |
| homeostatic | 9dpa | 70.55521691 | 59.86812798 | 65.21167244 | -0.236029706 |
| homeostatic | 9dpa | 113.5619898 | 119.7410214 | 116.6515056 | 0.075765096 |
| homeostatic | 9dpa | 36.08682306 | 30.52503987 | 33.30593147 | -0.23890886 |
| homeostatic | 9dpa | 46.88183798 | 41.89243874 | 44.38713836 | -0.166255909 |
| homeostatic | 9dpa | 50.71060437 | 59.41206418 | 55.06133428 | 0.228202244 |
| homeostatic | 9dpa | 86.35764288 | 80.49244653 | 83.42504471 | -0.102323396 |
| homeostatic | 9dpa | 45.4210416 | 47.81815527 | 46.61959844 | 0.081527721 |
| homeostatic | 9dpa | 18.66805518 | 11.854628 | 15.26134159 | -0.652092251 |
| homeostatic | 9dpa | 12.62531325 | 8.032209262 | 10.32876125 | -0.653057594 |
| homeostatic | 9dpa | 30.48209185 | 24.2598916 | 27.37099173 | -0.327070347 |
| homeostatic | 9dpa | 30.29639011 | 32.95110481 | 31.62374746 | 0.127844033 |
| homeostatic | 9dpa | 43.55882392 | 35.02097229 | 39.2898981 | -0.31637912 |
| homeostatic | 9dpa | 31.26635832 | 23.36167909 | 27.3140187 | -0.420735882 |
| homeostatic | 9dpa | 546.8023778 | 524.8879456 | 535.8451617 | -0.059389089 |
| homeostatic | 9dpa | 12.62210411 | 8.032209262 | 10.32715668 | -0.652466861 |
| homeostatic | 9dpa | 182.8795624 | 166.349961 | 174.6147617 | -0.139026014 |
| homeostatic | 9dpa | 14.03088729 | 22.03766917 | 18.03427823 | 0.650982079 |
| homeostatic | 9dpa | 24.4894727 | 20.87754321 | 22.68350796 | -0.227079727 |
| homeostatic | 9dpa | 227.7231216 | 231.028727 | 229.3759243 | 0.026566329 |
| homeostatic | 9dpa | 48.0404908 | 64.7285336 | 56.3845122 | 0.429526299 |
| homeostatic | 9dpa | 27.96142358 | 34.51691751 | 31.23917055 | 0.303838077 |
| homeostatic | 9dpa | 119.6686091 | 109.1939235 | 114.4312663 | -0.13104642 |
| homeostatic | 9dpa | 19.4351492 | 24.2560824 | 21.8456158 | 0.322832161 |
| homeostatic | 9dpa | 199.6841543 | 193.0368701 | 196.3605122 | -0.046550451 |
| homeostatic | 9dpa | 124.882456 | 120.0289886 | 122.4557223 | -0.057985829 |
| homeostatic | 9dpa | 479.6496563 | 468.980031 | 474.3148436 | -0.033500671 |
| homeostatic | 9dpa | 81.57365494 | 78.50127948 | 80.03746721 | -0.058066423 |
| homeostatic | 9dpa | 25.77149487 | 26.96369071 | 26.36759279 | 0.080010708 |
| homeostatic | 9dpa | 194.9127949 | 187.8592071 | 191.386001 | -0.054232647 |
| homeostatic | 9dpa | 154.252561 | 158.7911967 | 156.5218788 | 0.047059237 |
| homeostatic | 9dpa | 8.624624859 | 13.5374126 | 11.08101873 | 0.650863052 |
| homeostatic | 9dpa | 796.1668532 | 768.8422981 | 782.5045756 | -0.050221874 |
| homeostatic | 9dpa | 477.1017351 | 459.4498371 | 468.2757861 | -0.055804583 |
| homeostatic | 9dpa | 44.13916609 | 46.29509082 | 45.21712846 | 0.055260334 |
| homeostatic | 9dpa | 36.17707026 | 39.13755149 | 37.65731088 | 0.099121711 |
| homeostatic | 9dpa | 289.2301602 | 296.049934 | 292.6400471 | 0.033646726 |
| homeostatic | 9dpa | 217.9756153 | 214.2611691 | 216.1183922 | -0.026101143 |
| homeostatic | 9dpa | 45.65213083 | 34.0497236 | 39.85092721 | -0.423025615 |
| homeostatic | 9dpa | 24.46697724 | 16.7304478 | 20.59871252 | -0.545495079 |
| homeostatic | 9dpa | 42.6900632 | 36.38113952 | 39.53560136 | -0.226012529 |
| homeostatic | 9dpa | 32.80772845 | 31.27730573 | 32.04251709 | -0.065563885 |

| | | | | | |
|---|---|---|---|---|---|
| homeostatic | 9dpa | 19.03881323 | 22.65507583 | 20.84694453 | 0.254581269 |
| homeostatic | 9dpa | 31.56416649 | 25.33890885 | 28.45153767 | -0.315625817 |
| homeostatic | 9dpa | 76.500686 | 102.3154015 | 89.40804375 | 0.419497864 |
| homeostatic | 9dpa | 408.1273265 | 416.0526148 | 412.0899707 | 0.026335478 |
| homeostatic | 9dpa | 113.6786941 | 110.0468185 | 111.8627563 | -0.039122208 |
| homeostatic | 9dpa | 42.43945178 | 29.17560225 | 35.80752702 | -0.539775782 |
| homeostatic | 9dpa | 25.48140676 | 39.93219839 | 32.70680257 | 0.646654794 |
| homeostatic | 9dpa | 41.72032272 | 28.73178831 | 35.22605551 | -0.539231393 |
| homeostatic | 9dpa | 65.22570512 | 55.06387264 | 60.14478888 | -0.242213017 |
| homeostatic | 9dpa | 61.50061726 | 45.82850235 | 53.66455981 | -0.424389456 |
| homeostatic | 9dpa | 164.385949 | 161.6977472 | 163.0418481 | -0.025001823 |
| homeostatic | 9dpa | 48.70782177 | 31.1252004 | 39.91651109 | -0.646148586 |
| homeostatic | 9dpa | 22164.70069 | 22661.03463 | 22412.86766 | 0.032032781 |
| homeostatic | 9dpa | 14.421385 | 22.56163453 | 18.49150977 | 0.646793966 |
| homeostatic | 9dpa | 63.53120892 | 60.83031225 | 62.18076059 | -0.071752848 |
| homeostatic | 9dpa | 134.6137485 | 122.3301465 | 128.4719475 | -0.139243578 |
| homeostatic | 9dpa | 37.76962888 | 54.71236098 | 46.24099493 | 0.534816037 |
| homeostatic | 9dpa | 1561.409571 | 1531.14053 | 1546.275051 | -0.02760297 |
| homeostatic | 9dpa | 130.0601943 | 163.2240052 | 146.6420998 | 0.327490617 |
| homeostatic | 9dpa | 14432.93096 | 14315.8042 | 14374.36758 | -0.011432442 |
| homeostatic | 9dpa | 13417.27566 | 12943.79804 | 13180.53685 | -0.051839628 |
| homeostatic | 9dpa | 40.96015686 | 39.90356776 | 40.43186231 | -0.05268563 |
| homeostatic | 9dpa | 107.8542416 | 104.5268367 | 106.1905392 | -0.043368332 |
| homeostatic | 9dpa | 187.7166572 | 183.2897101 | 185.5031837 | -0.031172722 |
| homeostatic | 9dpa | 54.45977008 | 63.84904175 | 59.15440591 | 0.228518975 |
| homeostatic | 9dpa | 67.05290334 | 62.11122795 | 64.58206564 | -0.108254574 |
| homeostatic | 9dpa | 14.44209109 | 21.02484896 | 17.73347003 | 0.542539 |
| homeostatic | 9dpa | 28.58727371 | 26.57839044 | 27.58283207 | -0.100002778 |
| homeostatic | 9dpa | 27.61298084 | 20.4663502 | 24.03966552 | -0.433569024 |
| homeostatic | 9dpa | 58.54401669 | 53.89149152 | 56.21775411 | -0.125959066 |
| homeostatic | 9dpa | 167.0855388 | 174.3483714 | 170.7169551 | 0.060934837 |
| homeostatic | 9dpa | 111.9583713 | 120.41804 | 116.1882057 | 0.104081096 |
| homeostatic | 9dpa | 92897.09768 | 95626.00217 | 94261.54992 | 0.041771325 |
| homeostatic | 9dpa | 34.37865103 | 40.67484547 | 37.52674825 | 0.244417544 |
| homeostatic | 9dpa | 82.36084402 | 78.21523855 | 80.28804129 | -0.069577848 |
| homeostatic | 9dpa | 60.24541979 | 69.95072879 | 65.09807429 | 0.213920432 |
| homeostatic | 9dpa | 114.9724968 | 123.7535816 | 119.3630392 | 0.107514005 |
| homeostatic | 9dpa | 77.10823565 | 53.41113431 | 65.25968498 | -0.529420972 |
| homeostatic | 9dpa | 41.408349 | 39.78603838 | 40.59719369 | -0.053173484 |
| homeostatic | 9dpa | 68.04471606 | 61.08046439 | 64.56259022 | -0.160157975 |
| homeostatic | 9dpa | 605.4815366 | 613.2092758 | 609.3454062 | 0.01826249 |
| homeostatic | 9dpa | 24.75983353 | 27.59678349 | 26.17830851 | 0.16470944 |
| homeostatic | 9dpa | 101.7435446 | 105.6601938 | 103.7018692 | 0.052505257 |
| homeostatic | 9dpa | 149.3868439 | 133.0810492 | 141.2339465 | -0.167071304 |
| homeostatic | 9dpa | 56.00353566 | 52.90725371 | 54.45539468 | -0.082443039 |

| | | | | | |
|---|---|---|---|---|---|
| homeostatic | 9dpa | 26.4853073 | 19.84796459 | 23.16663594 | -0.416688642 |
| homeostatic | 9dpa | 29.85373205 | 20.53242588 | 25.19307896 | -0.541094572 |
| homeostatic | 9dpa | 88.4812099 | 104.2631439 | 96.37217688 | 0.237339334 |
| homeostatic | 9dpa | 17.4086935 | 27.19016623 | 22.29942986 | 0.643642453 |
| homeostatic | 9dpa | 16.17026211 | 11.00153549 | 13.5858988 | -0.560740575 |
| homeostatic | 9dpa | 36.90203531 | 57.61464688 | 47.2583411 | 0.642784069 |
| homeostatic | 9dpa | 36.90203531 | 57.61464688 | 47.2583411 | 0.642784069 |
| homeostatic | 9dpa | 35.34572759 | 47.37883575 | 41.36228167 | 0.421271118 |
| homeostatic | 9dpa | 77.86524288 | 92.0454035 | 84.95532319 | 0.242082151 |
| homeostatic | 9dpa | 1952.607338 | 1907.867686 | 1930.237512 | -0.033930785 |
| homeostatic | 9dpa | 21.84733975 | 28.89790122 | 25.37262049 | 0.403765738 |
| homeostatic | 9dpa | 376.5656566 | 348.6283687 | 362.5970127 | -0.110899078 |
| homeostatic | 9dpa | 136.2014806 | 131.9225895 | 134.0620351 | -0.053767679 |
| homeostatic | 9dpa | 41.94212551 | 43.28854596 | 42.61533574 | 0.055952695 |
| homeostatic | 9dpa | 54.6248509 | 52.67286206 | 53.64885648 | -0.063389127 |
| homeostatic | 9dpa | 78.31447773 | 57.89330096 | 68.10388934 | -0.436709488 |
| homeostatic | 9dpa | 259.760479 | 246.2537604 | 253.0071197 | -0.075973669 |
| homeostatic | 9dpa | 47.17068421 | 30.23890546 | 38.70479484 | -0.641555284 |
| homeostatic | 9dpa | 99.21795702 | 96.55403933 | 97.88599817 | -0.042995089 |
| homeostatic | 9dpa | 113.1843401 | 103.3163506 | 108.2503454 | -0.131948191 |
| homeostatic | 9dpa | 368.6111345 | 376.5307792 | 372.5709569 | 0.028308142 |
| homeostatic | 9dpa | 640.9003025 | 625.3344947 | 633.1173986 | -0.037325254 |
| homeostatic | 9dpa | 66.95735402 | 78.66525148 | 72.81130275 | 0.233089958 |
| homeostatic | 9dpa | 118.828282 | 107.4247529 | 113.1265174 | -0.146102058 |
| homeostatic | 9dpa | 51.96992443 | 41.87366565 | 46.92179504 | -0.310177775 |
| homeostatic | 9dpa | 11.68497562 | 17.15653856 | 14.42075709 | 0.556744048 |
| homeostatic | 9dpa | 2331.334055 | 2388.85564 | 2360.094847 | 0.034654899 |
| homeostatic | 9dpa | 30.49561191 | 33.86129844 | 32.17845518 | 0.153235051 |
| homeostatic | 9dpa | 210.1002858 | 201.0316327 | 205.5659593 | -0.064118435 |
| homeostatic | 9dpa | 56.59527325 | 55.37050786 | 55.98289056 | -0.040744213 |
| homeostatic | 9dpa | 2767.479133 | 2804.741142 | 2786.110138 | 0.018311138 |
| homeostatic | 9dpa | 63.78563037 | 59.50850421 | 61.64706729 | -0.102150429 |
| homeostatic | 9dpa | 99.92226961 | 104.1086302 | 102.0154499 | 0.051887402 |
| homeostatic | 9dpa | 29.10109957 | 18.68248347 | 23.89179152 | -0.639490661 |
| homeostatic | 9dpa | 64.26736588 | 41.29255628 | 52.77996108 | -0.638633505 |
| homeostatic | 9dpa | 322.0838584 | 325.9463803 | 324.0151193 | 0.015372317 |
| homeostatic | 9dpa | 1805.072277 | 1786.215738 | 1795.644008 | -0.01428755 |
| homeostatic | 9dpa | 152.3256092 | 156.1212926 | 154.2234509 | 0.035938606 |
| homeostatic | 9dpa | 214.5435088 | 218.8006384 | 216.6720736 | 0.025039674 |
| homeostatic | 9dpa | 170.9199099 | 177.3065925 | 174.1132512 | 0.050803771 |
| homeostatic | 9dpa | 59.47807828 | 62.11023436 | 60.79415632 | 0.059272124 |
| homeostatic | 9dpa | 66.70804929 | 70.32713593 | 68.51759261 | 0.077157768 |
| homeostatic | 9dpa | 163.7099321 | 166.021399 | 164.8656656 | 0.028680457 |
| homeostatic | 9dpa | 63.55640445 | 68.54695184 | 66.05167815 | 0.11721928 |
| homeostatic | 9dpa | 24.97347926 | 27.06255213 | 26.0180157 | 0.116885822 |

| | | | | | |
|---|---|---|---|---|---|
| homeostatic | 9dpa | 38.12886 | 39.58719167 | 38.85802584 | 0.049094592 |
| homeostatic | 9dpa | 1987.857042 | 2029.241651 | 2008.549347 | 0.030506315 |
| homeostatic | 9dpa | 108.4059174 | 113.1672186 | 110.786568 | 0.068119882 |
| homeostatic | 9dpa | 24.45203023 | 32.55862487 | 28.50532755 | 0.41473116 |
| homeostatic | 9dpa | 23.77519389 | 21.55956227 | 22.66737808 | -0.132823505 |
| homeostatic | 9dpa | 2398.911092 | 2360.466278 | 2379.688685 | -0.0236931 |
| homeostatic | 9dpa | 37.44013414 | 24.05089734 | 30.74551574 | -0.637627303 |
| homeostatic | 9dpa | 38.34364386 | 30.87418029 | 34.60891207 | -0.311157688 |
| homeostatic | 9dpa | 163.4470211 | 150.0866009 | 156.766811 | -0.119836336 |
| homeostatic | 9dpa | 42.1253692 | 33.67060405 | 37.89798662 | -0.323166727 |
| homeostatic | 9dpa | 153.9718723 | 166.1024153 | 160.0371438 | 0.108129193 |
| homeostatic | 9dpa | 164.3713168 | 157.2626409 | 160.8169789 | -0.064307246 |
| homeostatic | 9dpa | 80.80230321 | 67.80992182 | 74.30611251 | -0.251425739 |
| homeostatic | 9dpa | 106.2936797 | 108.3635166 | 107.3285981 | 0.03773748 |
| homeostatic | 9dpa | 164.8056975 | 123.8716923 | 144.3386949 | -0.412420255 |
| homeostatic | 9dpa | 55.77347828 | 42.02993219 | 48.90170523 | -0.408832594 |
| homeostatic | 9dpa | 66.2789091 | 49.75448623 | 58.01669766 | -0.413401223 |
| homeostatic | 9dpa | 338.1059144 | 319.1817824 | 328.6438484 | -0.083357923 |
| homeostatic | 9dpa | 117.6434293 | 111.1455457 | 114.3944875 | -0.081880982 |
| homeostatic | 9dpa | 31.70053358 | 39.68930205 | 35.69491782 | 0.324565805 |
| homeostatic | 9dpa | 20.83085517 | 25.88722672 | 23.35904095 | 0.314442186 |
| homeostatic | 9dpa | 23.38481216 | 36.33357053 | 29.85919134 | 0.635323374 |
| homeostatic | 9dpa | 34.91431235 | 33.92138509 | 34.41784872 | -0.060131872 |
| homeostatic | 9dpa | 188.561244 | 177.9713912 | 183.2663176 | -0.081468317 |
| homeostatic | 9dpa | 75.95187484 | 65.22039509 | 70.58613497 | -0.221358772 |
| homeostatic | 9dpa | 1963.551385 | 1935.287587 | 1949.419486 | -0.020538437 |
| homeostatic | 9dpa | 27.34917994 | 23.80013741 | 25.57465868 | -0.204798944 |
| homeostatic | 9dpa | 21.2433561 | 26.68869244 | 23.96602427 | 0.328482177 |
| homeostatic | 9dpa | 87.3717532 | 91.31858724 | 89.34517022 | 0.067391288 |
| homeostatic | 9dpa | 403.2506506 | 413.7099826 | 408.4803166 | 0.038578352 |
| homeostatic | 9dpa | 1784.579518 | 1820.114858 | 1802.347188 | 0.027336201 |
| homeostatic | 9dpa | 143.9879267 | 152.367167 | 148.1775468 | 0.083111898 |
| homeostatic | 9dpa | 29.91135954 | 26.44498743 | 28.17817349 | -0.185688711 |
| homeostatic | 9dpa | 45.49980254 | 34.09174703 | 39.79577479 | -0.417359839 |
| homeostatic | 9dpa | 272.7757006 | 278.4194053 | 275.5975529 | 0.023820594 |
| homeostatic | 9dpa | 331.8528922 | 328.3687032 | 330.1107977 | -0.019133966 |
| homeostatic | 9dpa | 24.20459235 | 34.99187319 | 29.59823277 | 0.53176293 |
| homeostatic | 9dpa | 33.21927035 | 28.74536657 | 30.98231846 | -0.208180174 |
| homeostatic | 9dpa | 41.3463929 | 39.78571078 | 40.56605184 | -0.056553125 |
| homeostatic | 9dpa | 27.11920228 | 17.48186722 | 22.30053475 | -0.633842284 |
| homeostatic | 9dpa | 44.45274119 | 55.44679636 | 49.94976877 | 0.31742092 |
| homeostatic | 9dpa | 36.2160608 | 43.01458769 | 39.61532424 | 0.245147513 |
| homeostatic | 9dpa | 164.8558918 | 159.7846925 | 162.3202922 | -0.047503564 |
| homeostatic | 9dpa | 60.40206814 | 53.90046648 | 57.15126731 | -0.160822326 |
| homeostatic | 9dpa | 20.05065013 | 21.93983057 | 20.99524035 | 0.140179181 |

| | | | | | |
|---|---|---|---|---|---|
| homeostatic | 9dpa | 257.3955904 | 246.4479587 | 251.9217746 | -0.060717947 |
| homeostatic | 9dpa | 495.7412336 | 514.2284715 | 504.9848525 | 0.050759484 |
| homeostatic | 9dpa | 15.04335101 | 10.21233007 | 12.62784054 | -0.557984273 |
| homeostatic | 9dpa | 60.56582593 | 64.34429717 | 62.45506155 | 0.089219398 |
| homeostatic | 9dpa | 17.55178352 | 14.51233429 | 16.0320589 | -0.275951564 |
| homeostatic | 9dpa | 15191.56676 | 14816.39079 | 15003.97877 | -0.036171371 |
| homeostatic | 9dpa | 161.2056033 | 104.061697 | 132.6336501 | -0.631648812 |
| homeostatic | 9dpa | 31.15478032 | 41.5352035 | 36.34499191 | 0.413902529 |
| homeostatic | 9dpa | 16814.60623 | 15946.96497 | 16380.7856 | -0.076459108 |
| homeostatic | 9dpa | 44.75434345 | 31.01556135 | 37.8849524 | -0.529188598 |
| homeostatic | 9dpa | 139.8112834 | 163.3653877 | 151.5883356 | 0.225398523 |
| homeostatic | 9dpa | 28.76434869 | 41.18176862 | 34.97305865 | 0.518445191 |
| homeostatic | 9dpa | 46.13210427 | 39.55788546 | 42.84499486 | -0.217865534 |
| homeostatic | 9dpa | 76.49675696 | 74.72229657 | 75.60952677 | -0.030927873 |
| homeostatic | 9dpa | 73.4279066 | 68.37497747 | 70.90144204 | -0.104281151 |
| homeostatic | 9dpa | 33.82191042 | 21.82757547 | 27.82474294 | -0.632024398 |
| homeostatic | 9dpa | 37.8370639 | 24.42865145 | 31.13285767 | -0.631828089 |
| homeostatic | 9dpa | 105.8047558 | 98.73127586 | 102.2680159 | -0.103140672 |
| homeostatic | 9dpa | 295.4706182 | 269.0378595 | 282.2542388 | -0.13508288 |
| homeostatic | 9dpa | 38.65622218 | 29.00656489 | 33.83139354 | -0.415827179 |
| homeostatic | 9dpa | 100.7260718 | 128.2955508 | 114.5108113 | 0.348261144 |
| homeostatic | 9dpa | 67.33797745 | 78.35345059 | 72.84571402 | 0.21886437 |
| homeostatic | 9dpa | 98.01454661 | 82.39937187 | 90.20695924 | -0.251077577 |
| homeostatic | 9dpa | 13.08774351 | 17.5222209 | 15.3049822 | 0.416687075 |
| homeostatic | 9dpa | 31.99813628 | 37.26286579 | 34.63050103 | 0.219468478 |
| homeostatic | 9dpa | 38.22324324 | 32.47740386 | 35.35032355 | -0.232476978 |
| homeostatic | 9dpa | 48.25617289 | 74.65180056 | 61.45398673 | 0.62963612 |
| homeostatic | 9dpa | 94.97735771 | 75.47255383 | 85.22495577 | -0.331187441 |
| homeostatic | 9dpa | 282.466819 | 278.4520946 | 280.4594568 | -0.017297424 |
| homeostatic | 9dpa | 460.368861 | 471.6174426 | 465.9931518 | 0.035587532 |
| homeostatic | 9dpa | 19.61781276 | 15.5832749 | 17.60054383 | -0.330463351 |
| homeostatic | 9dpa | 19.61781276 | 15.5832749 | 17.60054383 | -0.330463351 |
| homeostatic | 9dpa | 70.08414594 | 65.4301297 | 67.75713782 | -0.094347868 |
| homeostatic | 9dpa | 24.27955396 | 20.18618909 | 22.23287153 | -0.260999205 |
| homeostatic | 9dpa | 24.27955396 | 20.18618909 | 22.23287153 | -0.260999205 |
| homeostatic | 9dpa | 24.27955396 | 20.18618909 | 22.23287153 | -0.260999205 |
| homeostatic | 9dpa | 24.27955396 | 20.18618909 | 22.23287153 | -0.260999205 |
| homeostatic | 9dpa | 3090.83884 | 2999.399521 | 3045.11918 | -0.043632906 |
| homeostatic | 9dpa | 176.344739 | 180.3678777 | 178.3563084 | 0.030027826 |
| homeostatic | 9dpa | 75.85717325 | 56.62446668 | 66.24081996 | -0.423104832 |
| homeostatic | 9dpa | 75.03037359 | 79.21438271 | 77.12237815 | 0.076051207 |
| homeostatic | 9dpa | 22.97930034 | 21.71598369 | 22.34764201 | -0.093491947 |
| homeostatic | 9dpa | 256.9744597 | 262.7561979 | 259.8653288 | 0.028729529 |
| homeostatic | 9dpa | 63.83097491 | 44.59619523 | 54.21358507 | -0.516557368 |
| homeostatic | 9dpa | 227.2314058 | 240.2287699 | 233.7300878 | 0.079014576 |

| | | | | | |
|---|---|---|---|---|---|
| homeostatic | 9dpa | 294.8510184 | 275.6025727 | 285.2267956 | -0.095231863 |
| homeostatic | 9dpa | 283.0839784 | 291.7623601 | 287.4231693 | 0.04661694 |
| homeostatic | 9dpa | 515.8517426 | 497.3612379 | 506.6064903 | -0.052742846 |
| homeostatic | 9dpa | 31.90930483 | 39.45813006 | 35.68371744 | 0.303807399 |
| homeostatic | 9dpa | 16.54167041 | 11.38781447 | 13.96474244 | -0.538546971 |
| homeostatic | 9dpa | 391.7312487 | 407.1964389 | 399.4638438 | 0.056378623 |
| homeostatic | 9dpa | 36.04458859 | 32.42334571 | 34.23396715 | -0.155678542 |
| homeostatic | 9dpa | 497.4845265 | 506.5963186 | 502.0404226 | 0.022124393 |
| homeostatic | 9dpa | 87.09756937 | 85.35703594 | 86.22730265 | -0.042118277 |
| homeostatic | 9dpa | 469.1375315 | 464.2383364 | 466.687934 | -0.019086615 |
| homeostatic | 9dpa | 42.93330135 | 27.80943693 | 35.37136914 | -0.627772494 |
| homeostatic | 9dpa | 296.5605586 | 318.9936207 | 307.7770897 | 0.104078875 |
| homeostatic | 9dpa | 58.99444357 | 61.04801631 | 60.02122994 | 0.04830856 |
| homeostatic | 9dpa | 202.9802178 | 200.285707 | 201.6329624 | -0.025955771 |
| homeostatic | 9dpa | 729.7927794 | 692.63925 | 711.2160147 | -0.076185884 |
| homeostatic | 9dpa | 135.8514485 | 141.591712 | 138.7215802 | 0.060022246 |
| homeostatic | 9dpa | 36.14136423 | 44.71722969 | 40.42929696 | 0.309075786 |
| homeostatic | 9dpa | 291.3607265 | 285.1952371 | 288.2779818 | -0.034249945 |
| homeostatic | 9dpa | 83.26850083 | 79.96432871 | 81.61641477 | -0.051868192 |
| homeostatic | 9dpa | 89.12990889 | 76.19972826 | 82.66481858 | -0.22745103 |
| homeostatic | 9dpa | 20.7864997 | 13.44441505 | 17.11545737 | -0.627340992 |
| homeostatic | 9dpa | 22.58508296 | 27.8629643 | 25.22402363 | 0.304937546 |
| homeostatic | 9dpa | 35.88550593 | 40.38430881 | 38.13490737 | 0.168444594 |
| homeostatic | 9dpa | 111.413769 | 107.419573 | 109.416671 | -0.058272386 |
| homeostatic | 9dpa | 74.45664927 | 70.09341885 | 72.27503406 | -0.078367389 |
| homeostatic | 9dpa | 56.15956861 | 51.06064903 | 53.61010882 | -0.130920872 |
| homeostatic | 9dpa | 5037.437957 | 5153.16938 | 5095.303669 | 0.032726257 |
| homeostatic | 9dpa | 382.0045334 | 394.6749889 | 388.3397611 | 0.049326605 |
| homeostatic | 9dpa | 51.10328478 | 58.10669392 | 54.60498935 | 0.182790007 |
| homeostatic | 9dpa | 55.789972 | 53.41991419 | 54.60494309 | -0.060438203 |
| homeostatic | 9dpa | 953.2755315 | 941.3688602 | 947.3221959 | -0.017105225 |
| homeostatic | 9dpa | 18.71327966 | 12.9639197 | 15.83859968 | -0.528056203 |
| homeostatic | 9dpa | 76.79569053 | 81.01619256 | 78.90594155 | 0.067933234 |
| homeostatic | 9dpa | 55.55293017 | 50.41367258 | 52.98330137 | -0.141220591 |
| homeostatic | 9dpa | 68.64512067 | 65.87425203 | 67.25968635 | -0.054980722 |
| homeostatic | 9dpa | 866.8260445 | 904.3039416 | 885.5649931 | 0.06019578 |
| homeostatic | 9dpa | 100.6664935 | 106.708545 | 103.6875193 | 0.084659101 |
| homeostatic | 9dpa | 23.71569642 | 17.79733344 | 20.75651493 | -0.416145297 |
| homeostatic | 9dpa | 17.11832352 | 20.04115241 | 18.57973796 | 0.232174117 |
| homeostatic | 9dpa | 920.654329 | 926.8374756 | 923.7459023 | 0.010719271 |
| homeostatic | 9dpa | 45.15158053 | 29.29393966 | 37.2227601 | -0.623931172 |
| homeostatic | 9dpa | 101.4216196 | 105.4613071 | 103.4414634 | 0.051441042 |
| homeostatic | 9dpa | 361.3213534 | 349.379365 | 355.3503592 | -0.051765671 |
| homeostatic | 9dpa | 29.49065274 | 42.29729669 | 35.89397472 | 0.521574081 |
| homeostatic | 9dpa | 29.49065274 | 42.29729669 | 35.89397472 | 0.521574081 |

| | | | | | |
|---|---|---|---|---|---|
| homeostatic | 9dpa | 31.25169577 | 36.12081141 | 33.68625359 | 0.209634937 |
| homeostatic | 9dpa | 29.62533023 | 19.25268711 | 24.43900867 | -0.624179614 |
| homeostatic | 9dpa | 53.39343016 | 62.19305582 | 57.79324299 | 0.221868428 |
| homeostatic | 9dpa | 221.6899565 | 215.3723973 | 218.5311769 | -0.039356159 |
| homeostatic | 9dpa | 11.43257483 | 17.63694831 | 14.53476157 | 0.624331454 |
| homeostatic | 9dpa | 5606.254834 | 5697.600179 | 5651.927506 | 0.02359609 |
| homeostatic | 9dpa | 123.7694808 | 131.5739712 | 127.671726 | 0.088774637 |
| homeostatic | 9dpa | 169.23886 | 144.3088118 | 156.7738359 | -0.229665233 |
| homeostatic | 9dpa | 79.40256177 | 84.21484294 | 81.80870236 | 0.085531233 |
| homeostatic | 9dpa | 15.78905219 | 21.03170402 | 18.4103781 | 0.415426529 |
| homeostatic | 9dpa | 138.0272345 | 117.4920856 | 127.75966 | -0.232975805 |
| homeostatic | 9dpa | 27.65463424 | 20.7416349 | 24.19813457 | -0.417060214 |
| homeostatic | 9dpa | 25.7481789 | 17.98884062 | 21.86850976 | -0.517510864 |
| homeostatic | 9dpa | 39.64365645 | 35.27801736 | 37.4608369 | -0.160792702 |
| homeostatic | 9dpa | 801.9574042 | 776.2971931 | 789.1272987 | -0.048097989 |
| homeostatic | 9dpa | 119.5310712 | 101.4725996 | 110.5018354 | -0.237025982 |
| homeostatic | 9dpa | 36.19118041 | 25.31473594 | 30.75295817 | -0.516799184 |
| homeostatic | 9dpa | 42.24156116 | 33.91528369 | 38.07842243 | -0.316540275 |
| homeostatic | 9dpa | 7751.637748 | 8078.578394 | 7915.108071 | 0.059529733 |
| homeostatic | 9dpa | 391.9026745 | 359.5354427 | 375.7190586 | -0.123506357 |
| homeostatic | 9dpa | 43.66094711 | 50.99480843 | 47.32787777 | 0.222984774 |
| homeostatic | 9dpa | 21.88629743 | 14.19216028 | 18.03922886 | -0.622508815 |
| homeostatic | 9dpa | 42.6994457 | 36.31820524 | 39.50882547 | -0.229371 |
| homeostatic | 9dpa | 56.08300667 | 53.3768785 | 54.72994259 | -0.065693791 |
| homeostatic | 9dpa | 113.8958863 | 133.8535723 | 123.8747293 | 0.233379479 |
| homeostatic | 9dpa | 38.59065621 | 28.83868747 | 33.71467184 | -0.416978086 |
| homeostatic | 9dpa | 87.74388245 | 84.43465314 | 86.0892678 | -0.062093824 |
| homeostatic | 9dpa | 58.63226893 | 72.84040569 | 65.73633731 | 0.31283782 |
| homeostatic | 9dpa | 35.60546252 | 23.15166199 | 29.37856225 | -0.621174622 |
| homeostatic | 9dpa | 18.10881673 | 22.65385496 | 20.38133584 | 0.32113499 |
| homeostatic | 9dpa | 17.98431146 | 23.83192869 | 20.90812007 | 0.404999036 |
| homeostatic | 9dpa | 54.20643241 | 40.93892295 | 47.57267768 | -0.405042635 |
| homeostatic | 9dpa | 28.9703168 | 27.60122221 | 28.28576951 | -0.080652885 |
| homeostatic | 9dpa | 137.709868 | 141.5792119 | 139.6445399 | 0.041593465 |
| homeostatic | 9dpa | 50.67379113 | 53.0736614 | 51.87372627 | 0.071023601 |
| homeostatic | 9dpa | 37.84905562 | 36.44187233 | 37.14546397 | -0.055898701 |
| homeostatic | 9dpa | 4831.2063 | 4783.436947 | 4807.321623 | -0.014458804 |
| homeostatic | 9dpa | 29.82129201 | 19.36812462 | 24.59470832 | -0.620659016 |
| homeostatic | 9dpa | 27.94228344 | 29.23664162 | 28.58946253 | 0.064439008 |
| homeostatic | 9dpa | 21.42242161 | 32.94043625 | 27.18142893 | 0.62031394 |
| homeostatic | 9dpa | 36.39081578 | 34.34677086 | 35.36879332 | -0.079715844 |
| homeostatic | 9dpa | 44.18560086 | 49.08306278 | 46.63433182 | 0.152413141 |
| homeostatic | 9dpa | 15.13631165 | 10.31649042 | 12.72640103 | -0.552314979 |
| homeostatic | 9dpa | 59.12060151 | 51.71399463 | 55.41729807 | -0.189733472 |
| homeostatic | 9dpa | 25.51217293 | 31.53429662 | 28.52323477 | 0.305862998 |

| | | | | | |
|---|---|---|---|---|---|
| homeostatic | 9dpa | 65.16701001 | 70.30162269 | 67.73431635 | 0.102720253 |
| homeostatic | 9dpa | 140.4587898 | 162.0074934 | 151.2331416 | 0.205441666 |
| homeostatic | 9dpa | 61.94297242 | 67.61976426 | 64.78136834 | 0.123647153 |
| homeostatic | 9dpa | 88.54857308 | 80.40344483 | 84.47600895 | -0.140384296 |
| homeostatic | 9dpa | 188.9925231 | 161.2410606 | 175.1167918 | -0.228670437 |
| homeostatic | 9dpa | 86.75383253 | 74.28739168 | 80.52061211 | -0.222829473 |
| homeostatic | 9dpa | 104.9850365 | 89.18082985 | 97.08293317 | -0.235575912 |
| homeostatic | 9dpa | 88.44442108 | 94.58585302 | 91.51513705 | 0.098297157 |
| homeostatic | 9dpa | 25.38387303 | 36.08796841 | 30.73592072 | 0.50783985 |
| homeostatic | 9dpa | 117.9805068 | 124.0309567 | 121.0057318 | 0.071823008 |
| homeostatic | 9dpa | 167.826227 | 160.3655436 | 164.0958853 | -0.062822681 |
| homeostatic | 9dpa | 17.3345229 | 13.85134999 | 15.59293644 | -0.327113082 |
| homeostatic | 9dpa | 112.1542575 | 102.0275759 | 107.0909167 | -0.135426177 |
| homeostatic | 9dpa | 83.76762071 | 88.55451326 | 86.16106698 | 0.080955875 |
| homeostatic | 9dpa | 36.34992078 | 47.97563259 | 42.16277669 | 0.400569422 |
| homeostatic | 9dpa | 2366.402825 | 2412.807922 | 2389.605374 | 0.02775096 |
| homeostatic | 9dpa | 79.51919844 | 87.80909865 | 83.66414855 | 0.141010687 |
| homeostatic | 9dpa | 89.35453894 | 82.60184414 | 85.97819154 | -0.108228401 |
| homeostatic | 9dpa | 58.92661006 | 64.73897593 | 61.83279299 | 0.129853058 |
| homeostatic | 9dpa | 18.52346073 | 26.52513237 | 22.52429655 | 0.518127472 |
| homeostatic | 9dpa | 50.98619178 | 47.25285786 | 49.11952482 | -0.098377323 |
| homeostatic | 9dpa | 95.24440606 | 89.34324845 | 92.29382726 | -0.089809788 |
| homeostatic | 9dpa | 205.8423748 | 192.0424853 | 198.94243 | -0.099942955 |
| homeostatic | 9dpa | 43.37899765 | 46.99931479 | 45.18915622 | 0.110827194 |
| homeostatic | 9dpa | 346.5146828 | 338.7545548 | 342.6346188 | -0.032537258 |
| homeostatic | 9dpa | 14.14324635 | 9.213416507 | 11.67833143 | -0.618662652 |
| homeostatic | 9dpa | 28.86651321 | 38.10938472 | 33.48794897 | 0.403186445 |
| homeostatic | 9dpa | 141.1600777 | 133.0210113 | 137.0905445 | -0.083617464 |
| homeostatic | 9dpa | 155.3464224 | 151.2478226 | 153.2971225 | -0.042383493 |
| homeostatic | 9dpa | 44.01257084 | 58.08210591 | 51.04733837 | 0.400484554 |
| homeostatic | 9dpa | 53.46004537 | 40.03320487 | 46.74662512 | -0.417387583 |
| homeostatic | 9dpa | 74.21853808 | 69.55988571 | 71.88921189 | -0.084644962 |
| homeostatic | 9dpa | 58.83808216 | 56.41123299 | 57.62465758 | -0.071582862 |
| homeostatic | 9dpa | 25.55608885 | 36.50045522 | 31.02827203 | 0.514286515 |
| homeostatic | 9dpa | 100.6033757 | 97.38914318 | 98.99625942 | -0.052638904 |
| homeostatic | 9dpa | 33.16542629 | 25.27340956 | 29.21941792 | -0.391714695 |
| homeostatic | 9dpa | 31.103094 | 21.78875745 | 26.44592572 | -0.513336159 |
| homeostatic | 9dpa | 112.8012799 | 117.5667932 | 115.1840366 | 0.054466875 |
| homeostatic | 9dpa | 11.92537606 | 18.26703602 | 15.09620604 | 0.616609937 |
| homeostatic | 9dpa | 167.7267969 | 169.4067341 | 168.5667655 | 0.022510819 |
| homeostatic | 9dpa | 21.38082338 | 14.93820794 | 18.15951566 | -0.514818595 |
| homeostatic | 9dpa | 3536.949115 | 3469.389212 | 3503.169164 | -0.027796905 |
| homeostatic | 9dpa | 106.4940187 | 114.7479439 | 110.6209813 | 0.10454265 |
| homeostatic | 9dpa | 1581.959662 | 1559.322254 | 1570.640958 | -0.020641321 |
| homeostatic | 9dpa | 35.65554964 | 27.09381664 | 31.37468314 | -0.394967694 |

| | | | | | |
|---|---|---|---|---|---|
| homeostatic | 9dpa | 70.49333377 | 74.41831717 | 72.45582547 | 0.075472893 |
| homeostatic | 9dpa | 29.35590789 | 38.60593593 | 33.98092191 | 0.393844836 |
| homeostatic | 9dpa | 61.15358115 | 57.90675871 | 59.53016993 | -0.080443655 |
| homeostatic | 9dpa | 180.6237598 | 188.775171 | 184.6994654 | 0.064527708 |
| homeostatic | 9dpa | 49.58452214 | 53.11844844 | 51.35148529 | 0.08740248 |
| homeostatic | 9dpa | 31.56988448 | 48.34266212 | 39.9562733 | 0.614256208 |
| homeostatic | 9dpa | 107.725005 | 102.9808551 | 105.3529301 | -0.066715481 |
| homeostatic | 9dpa | 72.6892892 | 77.83020716 | 75.25974818 | 0.100530467 |
| homeostatic | 9dpa | 16.64792545 | 22.07710522 | 19.36251533 | 0.405128442 |
| homeostatic | 9dpa | 163.938811 | 159.163442 | 161.5511265 | -0.034920457 |
| homeostatic | 9dpa | 81.85710513 | 75.5243652 | 78.69073516 | -0.116099517 |
| homeostatic | 9dpa | 16.1363949 | 23.08875866 | 19.61257678 | 0.518027556 |
| homeostatic | 9dpa | 16.1363949 | 23.08875866 | 19.61257678 | 0.518027556 |
| homeostatic | 9dpa | 16.1363949 | 23.08875866 | 19.61257678 | 0.518027556 |
| homeostatic | 9dpa | 16.1363949 | 23.08875866 | 19.61257678 | 0.518027556 |
| homeostatic | 9dpa | 132.8853217 | 129.9512262 | 131.4182739 | -0.030297187 |
| homeostatic | 9dpa | 11.64804173 | 16.84139965 | 14.24472069 | 0.534720216 |
| homeostatic | 9dpa | 66.04605293 | 65.0500415 | 65.54804722 | -0.036139017 |
| homeostatic | 9dpa | 89.91034195 | 78.51179778 | 84.21106986 | -0.19425722 |
| homeostatic | 9dpa | 756.5353456 | 769.600132 | 763.0677388 | 0.023993682 |
| homeostatic | 9dpa | 52.43539776 | 50.35736506 | 51.39638141 | -0.057970753 |
| homeostatic | 9dpa | 38.1216622 | 47.0478269 | 42.58474455 | 0.303712473 |
| homeostatic | 9dpa | 72.69451955 | 75.11018476 | 73.90235215 | 0.055945772 |
| homeostatic | 9dpa | 71.70873761 | 46.94397447 | 59.32635604 | -0.611837807 |
| homeostatic | 9dpa | 1460.19776 | 1506.718653 | 1483.458206 | 0.044816105 |
| homeostatic | 9dpa | 20.07236825 | 15.25466947 | 17.66351886 | -0.395812434 |
| homeostatic | 9dpa | 1307.053018 | 1326.973199 | 1317.013108 | 0.022582486 |
| homeostatic | 9dpa | 20.48588991 | 26.83553101 | 23.66071046 | 0.39119826 |
| homeostatic | 9dpa | 23.90837502 | 33.92830433 | 28.91833967 | 0.505428818 |
| homeostatic | 9dpa | 33.25839951 | 21.75372374 | 27.50606163 | -0.611985048 |
| homeostatic | 9dpa | 28.02812127 | 21.23684819 | 24.63248473 | -0.399616599 |
| homeostatic | 9dpa | 342.3556068 | 324.7161181 | 333.5358625 | -0.077620169 |
| homeostatic | 9dpa | 66.21773614 | 46.71952908 | 56.46863261 | -0.502976236 |
| homeostatic | 9dpa | 24.92046353 | 16.30065997 | 20.61056175 | -0.612156225 |
| homeostatic | 9dpa | 89.86668624 | 93.1609047 | 91.51379547 | 0.044732226 |
| homeostatic | 9dpa | 27.44010301 | 25.60036224 | 26.52023262 | -0.085002656 |
| homeostatic | 9dpa | 47.8407633 | 49.08164131 | 48.4612023 | 0.043133306 |
| homeostatic | 9dpa | 29.85702026 | 33.15709118 | 31.50705572 | 0.148002514 |
| homeostatic | 9dpa | 239.2896886 | 258.7355563 | 249.0126225 | 0.110940828 |
| homeostatic | 9dpa | 104.7220601 | 99.19158194 | 101.956821 | -0.080552901 |
| homeostatic | 9dpa | 79.97552446 | 73.57810763 | 76.77681605 | -0.118140408 |
| homeostatic | 9dpa | 46.2456668 | 42.2610077 | 44.25333725 | -0.122801062 |
| homeostatic | 9dpa | 769.6532416 | 715.0907336 | 742.3719876 | -0.106611378 |
| homeostatic | 9dpa | 56.90663998 | 62.47050986 | 59.68857492 | 0.135304989 |
| homeostatic | 9dpa | 204.1865945 | 217.2274388 | 210.7070166 | 0.089871124 |

| | | | | | |
|---|---|---|---|---|---|
| homeostatic | 9dpa | 417.1138635 | 435.250555 | 426.1822093 | 0.061782805 |
| homeostatic | 9dpa | 10.37296204 | 15.87494488 | 13.12395346 | 0.611854341 |
| homeostatic | 9dpa | 20.98436855 | 24.34976217 | 22.66706536 | 0.209178142 |
| homeostatic | 9dpa | 43.82222872 | 39.78528867 | 41.80375869 | -0.144332389 |
| homeostatic | 9dpa | 65.7075756 | 56.79813411 | 61.25285485 | -0.211059427 |
| homeostatic | 9dpa | 22.58940214 | 25.52078437 | 24.05509325 | 0.175682276 |
| homeostatic | 9dpa | 4153.780312 | 4242.460493 | 4198.120403 | 0.030621616 |
| homeostatic | 9dpa | 169.0865017 | 156.2682944 | 162.6773981 | -0.114764865 |
| homeostatic | 9dpa | 34.22371416 | 24.03405941 | 29.12888678 | -0.508454649 |
| homeostatic | 9dpa | 157.7595012 | 155.7198377 | 156.7396695 | -0.027272353 |
| homeostatic | 9dpa | 39.86644219 | 41.67785401 | 40.7721481 | 0.06670314 |
| homeostatic | 9dpa | 556.1512993 | 565.5447855 | 560.8480424 | 0.022268138 |
| homeostatic | 9dpa | 85.54914433 | 90.88502015 | 88.21708224 | 0.08964887 |
| homeostatic | 9dpa | 163.6358721 | 149.7273345 | 156.6816033 | -0.128950636 |
| homeostatic | 9dpa | 36.01575192 | 39.24740538 | 37.63157865 | 0.12026444 |
| homeostatic | 9dpa | 16.10953726 | 22.98438444 | 19.54696085 | 0.513140256 |
| homeostatic | 9dpa | 120.1130006 | 103.5662493 | 111.839625 | -0.213815497 |
| homeostatic | 9dpa | 136.5088772 | 128.1322149 | 132.3205461 | -0.087904278 |
| homeostatic | 9dpa | 125.827889 | 157.0696243 | 141.4487566 | 0.319512871 |
| homeostatic | 9dpa | 198.0445646 | 200.4315115 | 199.238038 | 0.022585425 |
| homeostatic | 9dpa | 49.48884196 | 37.15885525 | 43.32384861 | -0.414891951 |
| homeostatic | 9dpa | 9.873587355 | 15.05724721 | 12.46541728 | 0.609953605 |
| homeostatic | 9dpa | 152.8539511 | 146.817233 | 149.8355921 | -0.063547512 |
| homeostatic | 9dpa | 33.55947494 | 31.38746204 | 32.47346849 | -0.07709136 |
| homeostatic | 9dpa | 49.57464516 | 37.46212101 | 43.51838309 | -0.405388259 |
| homeostatic | 9dpa | 46.19534195 | 60.75949591 | 53.47741893 | 0.395339745 |
| homeostatic | 9dpa | 218.5946219 | 203.585118 | 211.08987 | -0.103040189 |
| homeostatic | 9dpa | 101.9451276 | 82.043723 | 91.99442531 | -0.312796801 |
| homeostatic | 9dpa | 216.9855001 | 209.2933282 | 213.1394142 | -0.051985154 |
| homeostatic | 9dpa | 694.6526325 | 681.4250256 | 688.0388291 | -0.026133835 |
| homeostatic | 9dpa | 26.68913328 | 32.69627873 | 29.692706 | 0.290546076 |
| homeostatic | 9dpa | 193.0740332 | 188.2627336 | 190.6683834 | -0.038919386 |
| homeostatic | 9dpa | 45.64157064 | 32.1930857 | 38.91732817 | -0.503500038 |
| homeostatic | 9dpa | 106.4657068 | 113.9027384 | 110.1842226 | 0.098300338 |
| homeostatic | 9dpa | 29.51713363 | 24.1222847 | 26.81970917 | -0.292228042 |
| homeostatic | 9dpa | 83.68905982 | 96.13419494 | 89.91162738 | 0.199749491 |
| homeostatic | 9dpa | 366.7742316 | 359.1871511 | 362.9806913 | -0.030214714 |
| homeostatic | 9dpa | 17.931902 | 19.74169844 | 18.83680022 | 0.132378445 |
| homeostatic | 9dpa | 95.05443678 | 103.6250248 | 99.3397308 | 0.125908381 |
| homeostatic | 9dpa | 18.56562167 | 24.51365637 | 21.53963902 | 0.399810056 |
| homeostatic | 9dpa | 179.2506796 | 183.1957732 | 181.2232264 | 0.031765575 |
| homeostatic | 9dpa | 9.094093617 | 13.84762309 | 11.47085835 | 0.607873914 |
| homeostatic | 9dpa | 47.8107809 | 31.4201127 | 39.6154468 | -0.605780213 |
| homeostatic | 9dpa | 29.12918811 | 20.50950143 | 24.81934477 | -0.508374623 |
| homeostatic | 9dpa | 20.51514382 | 29.26155282 | 24.88834832 | 0.510436339 |

| | | | | | |
|---|---|---|---|---|---|
| homeostatic | 9dpa | 32.4749031 | 40.23944753 | 36.35717531 | 0.307581092 |
| homeostatic | 9dpa | 49.53342801 | 43.10260687 | 46.31801744 | -0.200734211 |
| homeostatic | 9dpa | 25.86625058 | 28.55594346 | 27.21109702 | 0.137713454 |
| homeostatic | 9dpa | 16.33971786 | 11.36684691 | 13.85328238 | -0.526232977 |
| homeostatic | 9dpa | 81.5895229 | 75.62747295 | 78.60849792 | -0.107520792 |
| homeostatic | 9dpa | 32.55147028 | 46.04901768 | 39.30024398 | 0.499875354 |
| homeostatic | 9dpa | 751.0386357 | 702.8298982 | 726.934267 | -0.095587293 |
| homeostatic | 9dpa | 23.3042758 | 25.46881838 | 24.38654709 | 0.124014689 |
| homeostatic | 9dpa | 74.97560046 | 81.65736895 | 78.31648471 | 0.124031909 |
| homeostatic | 9dpa | 208.9073448 | 201.1806887 | 205.0440167 | -0.058516639 |
| homeostatic | 9dpa | 29.47871981 | 24.04323162 | 26.76097571 | -0.292795087 |
| homeostatic | 9dpa | 71.94153112 | 84.40659924 | 78.17406518 | 0.22952611 |
| homeostatic | 9dpa | 257.8216298 | 250.9962234 | 254.4089266 | -0.030633387 |
| homeostatic | 9dpa | 100.1856213 | 124.7151534 | 112.4503874 | 0.315691812 |
| homeostatic | 9dpa | 21.94754658 | 31.42241543 | 26.68498101 | 0.515516466 |
| homeostatic | 9dpa | 33.3953061 | 25.38613512 | 29.39072061 | -0.392620124 |
| homeostatic | 9dpa | 29.4872462 | 22.48101542 | 25.98413081 | -0.389458375 |
| homeostatic | 9dpa | 28721.12712 | 29676.02007 | 29198.57359 | 0.047176949 |
| homeostatic | 9dpa | 54.96062381 | 53.02775462 | 53.99418922 | -0.060666363 |
| homeostatic | 9dpa | 331.5409126 | 309.7687863 | 320.6548495 | -0.097909373 |
| homeostatic | 9dpa | 331.5409126 | 309.7687863 | 320.6548495 | -0.097909373 |
| homeostatic | 9dpa | 71.03696455 | 53.73156997 | 62.38426726 | -0.402556304 |
| homeostatic | 9dpa | 60.901786 | 56.52299268 | 58.71238934 | -0.102256359 |
| homeostatic | 9dpa | 184.1466855 | 176.9249697 | 180.5358276 | -0.058247935 |
| homeostatic | 9dpa | 23.33389673 | 16.43383792 | 19.88386732 | -0.503545045 |
| homeostatic | 9dpa | 25.00054082 | 35.34727962 | 30.17391022 | 0.500731243 |
| homeostatic | 9dpa | 953.748152 | 994.2384656 | 973.9933088 | 0.059523245 |
| homeostatic | 9dpa | 27.33247458 | 19.2157862 | 23.27413039 | -0.509152583 |
| homeostatic | 9dpa | 1810.640214 | 1792.792717 | 1801.716465 | -0.012340321 |
| homeostatic | 9dpa | 22.69679 | 19.24230021 | 20.9695451 | -0.241563999 |
| homeostatic | 9dpa | 15.62168605 | 10.86594713 | 13.24381659 | -0.526029941 |
| homeostatic | 9dpa | 34.73860551 | 37.27595346 | 36.00727948 | 0.095187931 |
| homeostatic | 9dpa | 1441.852934 | 1497.869571 | 1469.861253 | 0.054824164 |
| homeostatic | 9dpa | 25.3893355 | 19.40185372 | 22.39559461 | -0.388988129 |
| homeostatic | 9dpa | 88.77136907 | 81.58211659 | 85.17674283 | -0.120129751 |
| homeostatic | 9dpa | 66.30069151 | 64.50595484 | 65.40332317 | -0.046024543 |
| homeostatic | 9dpa | 855.3254273 | 842.8610028 | 849.0932151 | -0.02174045 |
| homeostatic | 9dpa | 131.8787625 | 94.69560844 | 113.2871855 | -0.478217534 |
| homeostatic | 9dpa | 33.63541467 | 38.53883295 | 36.08712381 | 0.199254926 |
| homeostatic | 9dpa | 65.29539593 | 68.95921642 | 67.12730617 | 0.07446286 |
| homeostatic | 9dpa | 170.6694521 | 167.5694326 | 169.1194424 | -0.034053174 |
| homeostatic | 9dpa | 459.2735513 | 352.6864885 | 405.9800199 | -0.381047051 |
| homeostatic | 9dpa | 215.2720841 | 204.7519139 | 210.011999 | -0.076369276 |
| homeostatic | 9dpa | 27.69422928 | 36.39397849 | 32.04410388 | 0.393912914 |
| homeostatic | 9dpa | 67.48378271 | 61.6712259 | 64.5775043 | -0.128072736 |

| | | | | | |
|---|---|---|---|---|---|
| homeostatic | 9dpa | 13.25139356 | 20.12382331 | 16.68760843 | 0.603223489 |
| homeostatic | 9dpa | 9.181052269 | 13.95330745 | 11.56717986 | 0.604006833 |
| homeostatic | 9dpa | 1310.980829 | 1349.403112 | 1330.19197 | 0.042591672 |
| homeostatic | 9dpa | 74.70891893 | 77.46659463 | 76.08775678 | 0.053215251 |
| homeostatic | 9dpa | 146.673686 | 141.2830163 | 143.9783512 | -0.054128155 |
| homeostatic | 9dpa | 36.78511134 | 34.27134271 | 35.52822703 | -0.095383863 |
| homeostatic | 9dpa | 30.28560933 | 29.08840181 | 29.68700557 | -0.049866125 |
| homeostatic | 9dpa | 68.00489348 | 72.12610593 | 70.06549971 | 0.079265876 |
| homeostatic | 9dpa | 16.20238958 | 10.69593728 | 13.44916343 | -0.602988248 |
| homeostatic | 9dpa | 2056.481426 | 2028.666387 | 2042.573907 | -0.020715023 |
| homeostatic | 9dpa | 187.4027988 | 161.5254702 | 174.4641345 | -0.213942707 |
| homeostatic | 9dpa | 27293.91442 | 26833.86604 | 27063.89023 | -0.024440108 |
| homeostatic | 9dpa | 711.1325391 | 727.6532898 | 719.3929145 | 0.034736173 |
| homeostatic | 9dpa | 24.4619102 | 23.10501338 | 23.78346179 | -0.101484625 |
| homeostatic | 9dpa | 194.7668276 | 206.3180736 | 200.5424506 | 0.08255684 |
| homeostatic | 9dpa | 25.13094835 | 30.75311089 | 27.94202962 | 0.286130115 |
| homeostatic | 9dpa | 37.80128555 | 43.23358395 | 40.51743475 | 0.196635894 |
| homeostatic | 9dpa | 661.7009467 | 641.4408997 | 651.5709232 | -0.045809089 |
| homeostatic | 9dpa | 296.6449408 | 289.1706605 | 292.9078006 | -0.037570705 |
| homeostatic | 9dpa | 52.84882953 | 57.67439807 | 55.2616138 | 0.123697825 |
| homeostatic | 9dpa | 31.80363834 | 33.9445117 | 32.87407502 | 0.076438206 |
| homeostatic | 9dpa | 40.38036332 | 28.50290181 | 34.44163256 | -0.502514866 |
| homeostatic | 9dpa | 51.94886186 | 50.19159122 | 51.07022654 | -0.055888102 |
| homeostatic | 9dpa | 55.98823806 | 58.87619903 | 57.43221855 | 0.069580179 |
| homeostatic | 9dpa | 25.46346213 | 16.78449148 | 21.1239768 | -0.601081922 |
| homeostatic | 9dpa | 22.32441831 | 31.5310293 | 26.92772381 | 0.497189152 |
| homeostatic | 9dpa | 16.79216507 | 22.0146707 | 19.40341788 | 0.390237141 |
| homeostatic | 9dpa | 47.62456031 | 67.77686163 | 57.70071097 | 0.508793883 |
| homeostatic | 9dpa | 21.02149525 | 23.21578702 | 22.11864113 | 0.138014334 |
| homeostatic | 9dpa | 23.00071484 | 19.3331117 | 21.16691327 | -0.252670336 |
| homeostatic | 9dpa | 2976.048262 | 3013.025176 | 2994.536719 | 0.018897183 |
| homeostatic | 9dpa | 386.1362174 | 381.1506178 | 383.6434176 | -0.021255528 |
| homeostatic | 9dpa | 39.30080606 | 36.34920421 | 37.82500514 | -0.108692403 |
| homeostatic | 9dpa | 33.35854125 | 41.83136402 | 37.59495263 | 0.323064174 |
| homeostatic | 9dpa | 512.8342612 | 524.0264619 | 518.4303615 | 0.032224623 |
| homeostatic | 9dpa | 56.067272 | 50.8835779 | 53.47542495 | -0.141221591 |
| homeostatic | 9dpa | 25.68074648 | 23.57962815 | 24.63018731 | -0.124488789 |
| homeostatic | 9dpa | 50.79728008 | 56.96266542 | 53.87997275 | 0.157826906 |
| homeostatic | 9dpa | 60.27658548 | 65.01621285 | 62.64639917 | 0.106658862 |
| homeostatic | 9dpa | 858.5116132 | 829.1319904 | 843.8218018 | -0.049696424 |
| homeostatic | 9dpa | 67.97644374 | 47.68245023 | 57.82944699 | -0.512373531 |
| homeostatic | 9dpa | 115.0592403 | 125.6965908 | 120.3779156 | 0.127036454 |
| homeostatic | 9dpa | 41.75704865 | 45.02999598 | 43.39352232 | 0.108490905 |
| homeostatic | 9dpa | 89.71288325 | 85.89429756 | 87.8035904 | -0.067205314 |
| homeostatic | 9dpa | 17.24639598 | 11.35372822 | 14.3000621 | -0.599971811 |

| | | | | | |
|---|---|---|---|---|---|
| homeostatic | 9dpa | 121.4957297 | 127.3919234 | 124.4438265 | 0.070516092 |
| homeostatic | 9dpa | 113.4002359 | 108.1004483 | 110.7503421 | -0.074475597 |
| homeostatic | 9dpa | 69.06864011 | 71.3658088 | 70.21722446 | 0.04348693 |
| homeostatic | 9dpa | 636.3213701 | 645.7242367 | 641.0228034 | 0.020009845 |
| homeostatic | 9dpa | 15836.62441 | 15283.10123 | 15559.86282 | -0.051371221 |
| homeostatic | 9dpa | 24.7683638 | 21.38304056 | 23.07570218 | -0.205666421 |
| homeostatic | 9dpa | 29.87068603 | 36.5338398 | 33.20226292 | 0.292833191 |
| homeostatic | 9dpa | 127.0651123 | 132.089624 | 129.5773681 | 0.05486906 |
| homeostatic | 9dpa | 59.12111251 | 72.41003687 | 65.76557469 | 0.293289306 |
| homeostatic | 9dpa | 71.05063531 | 61.82469926 | 66.43766729 | -0.199549751 |
| homeostatic | 9dpa | 38.43520987 | 30.99173174 | 34.7134708 | -0.311624314 |
| homeostatic | 9dpa | 556.1804261 | 549.2456894 | 552.7130577 | -0.019205459 |
| homeostatic | 9dpa | 39.63008734 | 32.12455237 | 35.87731985 | -0.304337759 |
| homeostatic | 9dpa | 55.13930059 | 57.99873084 | 56.56901572 | 0.061130316 |
| homeostatic | 9dpa | 104.1631034 | 79.43606589 | 91.79958465 | -0.390675897 |
| homeostatic | 9dpa | 3846.913207 | 3675.270198 | 3761.091703 | -0.065838334 |
| homeostatic | 9dpa | 31.8296067 | 34.96898646 | 33.39929658 | 0.139065703 |
| homeostatic | 9dpa | 25.82199126 | 33.57440819 | 29.69819973 | 0.380351825 |
| homeostatic | 9dpa | 20.60591605 | 16.80067083 | 18.70329344 | -0.30009014 |
| homeostatic | 9dpa | 20.70769165 | 27.13142613 | 23.91955889 | 0.389606148 |
| homeostatic | 9dpa | 30.88826953 | 28.94410224 | 29.91618589 | -0.087309155 |
| homeostatic | 9dpa | 84.93978479 | 81.03184315 | 82.98581397 | -0.068574864 |
| homeostatic | 9dpa | 23.57341779 | 35.62484618 | 29.59913199 | 0.595726266 |
| homeostatic | 9dpa | 97.75129376 | 74.47777768 | 86.11453572 | -0.392320258 |
| homeostatic | 9dpa | 23.35319971 | 16.49143116 | 19.92231543 | -0.503527015 |
| homeostatic | 9dpa | 21.55146254 | 18.56058428 | 20.05602341 | -0.210251296 |
| homeostatic | 9dpa | 38.83928773 | 42.70104734 | 40.77016753 | 0.136282222 |
| homeostatic | 9dpa | 37.1076592 | 32.22777213 | 34.66771567 | -0.200831458 |
| homeostatic | 9dpa | 103.4389302 | 118.3177886 | 110.8783594 | 0.193525538 |
| homeostatic | 9dpa | 38.33485973 | 27.12475948 | 32.7298096 | -0.500386048 |
| homeostatic | 9dpa | 13.85359155 | 11.42608524 | 12.6398384 | -0.272446976 |
| homeostatic | 9dpa | 47.88063226 | 33.92140109 | 40.90101668 | -0.49864598 |
| homeostatic | 9dpa | 30.23132755 | 35.00823358 | 32.61978057 | 0.207468277 |
| homeostatic | 9dpa | 95.36246145 | 89.69433575 | 92.5283986 | -0.087673227 |
| homeostatic | 9dpa | 169.2082002 | 159.3558534 | 164.2820268 | -0.083256192 |
| homeostatic | 9dpa | 36.13253124 | 33.41980562 | 34.77616843 | -0.099099008 |
| homeostatic | 9dpa | 53.18791306 | 43.39135904 | 48.28963605 | -0.2942845 |
| homeostatic | 9dpa | 29.77786857 | 32.72958754 | 31.25372806 | 0.141904784 |
| homeostatic | 9dpa | 20.44309103 | 17.45031653 | 18.94670378 | -0.231355408 |
| homeostatic | 9dpa | 37.66677773 | 36.09657536 | 36.88167655 | -0.051326732 |
| homeostatic | 9dpa | 267.1861964 | 261.1137821 | 264.1499892 | -0.032009006 |
| homeostatic | 9dpa | 68.64296057 | 85.21163475 | 76.92729766 | 0.310414816 |
| homeostatic | 9dpa | 38.64823891 | 27.49510899 | 33.07167395 | -0.492568949 |
| homeostatic | 9dpa | 25.58470888 | 36.07276158 | 30.82873523 | 0.49506839 |
| homeostatic | 9dpa | 174.1157363 | 178.7628699 | 176.4393031 | 0.031149241 |

| | | | | | |
|---|---|---|---|---|---|
| homeostatic | 9dpa | 2304.120159 | 2319.606803 | 2311.863481 | 0.010617946 |
| homeostatic | 9dpa | 11.69240608 | 17.65962399 | 14.67601503 | 0.594081678 |
| homeostatic | 9dpa | 106.7501994 | 92.34838937 | 99.54929437 | -0.208954554 |
| homeostatic | 9dpa | 253.5334479 | 239.0890815 | 246.3112647 | -0.085364673 |
| homeostatic | 9dpa | 94.72182121 | 96.81825136 | 95.77003629 | 0.041624248 |
| homeostatic | 9dpa | 65.53889438 | 86.53697392 | 76.03793415 | 0.400525554 |
| homeostatic | 9dpa | 17.86279249 | 20.62289211 | 19.2428423 | 0.208690323 |
| homeostatic | 9dpa | 2581.866354 | 2520.250149 | 2551.058251 | -0.034505306 |
| homeostatic | 9dpa | 93.42793296 | 98.59523916 | 96.01158606 | 0.07758806 |
| homeostatic | 9dpa | 26.00758379 | 24.40181801 | 25.2047009 | -0.107030249 |
| homeostatic | 9dpa | 101.1625066 | 109.7255793 | 105.4440429 | 0.113193722 |
| homeostatic | 9dpa | 46.5052578 | 37.8388966 | 42.1720772 | -0.296722348 |
| homeostatic | 9dpa | 63.28022148 | 95.30581731 | 79.2930194 | 0.591049138 |
| homeostatic | 9dpa | 466.5520566 | 484.6738566 | 475.6129566 | 0.056196552 |
| homeostatic | 9dpa | 66.7796796 | 71.32191168 | 69.05079564 | 0.089501957 |
| homeostatic | 9dpa | 50.13778947 | 38.19977601 | 44.16878274 | -0.394504063 |
| homeostatic | 9dpa | 39.24778139 | 55.43008464 | 47.33893301 | 0.497544025 |
| homeostatic | 9dpa | 45.01705386 | 36.84162714 | 40.9293405 | -0.288646188 |
| homeostatic | 9dpa | 64.60637564 | 52.97198871 | 58.78918217 | -0.285512452 |
| homeostatic | 9dpa | 162.3333716 | 157.8961414 | 160.1147565 | -0.037070473 |
| homeostatic | 9dpa | 25.51115084 | 27.49985336 | 26.5055021 | 0.102746168 |
| homeostatic | 9dpa | 23.90199783 | 15.89110682 | 19.89655232 | -0.591211653 |
| homeostatic | 9dpa | 17.04618584 | 15.14000442 | 16.09309513 | -0.181067371 |
| homeostatic | 9dpa | 58.79813195 | 67.20204845 | 63.0000902 | 0.193135316 |
| homeostatic | 9dpa | 35.60424457 | 40.91678669 | 38.26051563 | 0.202217727 |
| homeostatic | 9dpa | 465.6294714 | 484.5358799 | 475.0826756 | 0.056055077 |
| homeostatic | 9dpa | 47344.54118 | 48598.5502 | 47971.54569 | 0.037727728 |
| homeostatic | 9dpa | 3312.007021 | 3366.065773 | 3339.036397 | 0.023415962 |
| homeostatic | 9dpa | 50.09080487 | 54.28898759 | 52.18989623 | 0.112024225 |
| homeostatic | 9dpa | 38.97176263 | 40.61642316 | 39.79409289 | 0.046545318 |
| homeostatic | 9dpa | 208.3905504 | 217.8244886 | 213.1075195 | 0.060369079 |
| homeostatic | 9dpa | 1271.210456 | 1231.551142 | 1251.380799 | -0.046083826 |
| homeostatic | 9dpa | 39.09204092 | 35.67434687 | 37.3831939 | -0.132502655 |
| homeostatic | 9dpa | 24.07839195 | 17.07328741 | 20.57583968 | -0.494039993 |
| homeostatic | 9dpa | 58.61022938 | 56.25165105 | 57.43094022 | -0.061968993 |
| homeostatic | 9dpa | 97.21719374 | 85.02025895 | 91.11872635 | -0.192052341 |
| homeostatic | 9dpa | 19.61529496 | 13.84008693 | 16.72769095 | -0.505597565 |
| homeostatic | 9dpa | 47.31426865 | 45.14227951 | 46.22827408 | -0.06095534 |
| homeostatic | 9dpa | 97.65046842 | 105.0373613 | 101.3439149 | 0.103012331 |
| homeostatic | 9dpa | 108.7934841 | 102.3870097 | 105.5902469 | -0.089149137 |
| homeostatic | 9dpa | 13.86390836 | 9.213416507 | 11.53866243 | -0.589746775 |
| homeostatic | 9dpa | 500.5353458 | 484.4051159 | 492.4702308 | -0.046048593 |
| homeostatic | 9dpa | 63.82704291 | 51.91365571 | 57.87034931 | -0.297531831 |
| homeostatic | 9dpa | 36.84503704 | 28.30274412 | 32.57389058 | -0.379013479 |
| homeostatic | 9dpa | 107.8216731 | 104.1202404 | 105.9709567 | -0.049268984 |

| | | | | | |
|---|---|---|---|---|---|
| homeostatic | 9dpa | 47.70382851 | 41.46766022 | 44.58574437 | -0.204733587 |
| homeostatic | 9dpa | 258.0398205 | 308.1697121 | 283.1047663 | 0.256182598 |
| homeostatic | 9dpa | 99.67716415 | 86.15923877 | 92.91820146 | -0.210607043 |
| homeostatic | 9dpa | 20.82233167 | 24.33406564 | 22.57819865 | 0.220488918 |
| homeostatic | 9dpa | 32.11948597 | 24.54857281 | 28.33402939 | -0.389275144 |
| homeostatic | 9dpa | 41.57804772 | 38.43333005 | 40.00568889 | -0.111616247 |
| homeostatic | 9dpa | 46.20016391 | 60.40861454 | 53.30438923 | 0.386444857 |
| homeostatic | 9dpa | 97.78862687 | 90.8064933 | 94.29756008 | -0.103772003 |
| homeostatic | 9dpa | 25.28469546 | 23.27566403 | 24.28017975 | -0.122263762 |
| homeostatic | 9dpa | 33.41927981 | 28.87998921 | 31.14963451 | -0.209769311 |
| homeostatic | 9dpa | 170.422374 | 182.2416803 | 176.3320271 | 0.094526355 |
| homeostatic | 9dpa | 26.83639776 | 24.24901276 | 25.54270526 | -0.152812259 |
| homeostatic | 9dpa | 236.8537697 | 246.6352076 | 241.7444887 | 0.061433193 |
| homeostatic | 9dpa | 564.0414574 | 584.0755808 | 574.0585191 | 0.051372139 |
| homeostatic | 9dpa | 206.0962497 | 217.1924813 | 211.6443655 | 0.076305582 |
| homeostatic | 9dpa | 142.934895 | 148.576894 | 145.7558945 | 0.05452369 |
| homeostatic | 9dpa | 63.04754917 | 44.94666269 | 53.99710593 | -0.488693974 |
| homeostatic | 9dpa | 237.0759357 | 223.8322206 | 230.4540781 | -0.081864864 |
| homeostatic | 9dpa | 127.7750622 | 119.1672923 | 123.4711773 | -0.097818289 |
| homeostatic | 9dpa | 38.86930062 | 31.80550787 | 35.33740425 | -0.287388278 |
| homeostatic | 9dpa | 113.5166276 | 117.895475 | 115.7060513 | 0.043623835 |
| homeostatic | 9dpa | 57.67311007 | 54.02274383 | 55.84792695 | -0.09434963 |
| homeostatic | 9dpa | 53.64072364 | 38.34354849 | 45.99213607 | -0.483945748 |
| homeostatic | 9dpa | 901.7731785 | 907.0125604 | 904.3928694 | 0.011640255 |
| homeostatic | 9dpa | 57.0612029 | 43.95893275 | 50.51006782 | -0.37569517 |
| homeostatic | 9dpa | 119.9724008 | 123.1793952 | 121.575898 | 0.039135372 |
| homeostatic | 9dpa | 15.57407447 | 22.30866919 | 18.94137183 | 0.516752044 |
| homeostatic | 9dpa | 18.05575073 | 12.80496556 | 15.43035815 | -0.493008955 |
| homeostatic | 9dpa | 159.4845062 | 164.285153 | 161.8848296 | 0.0430429 |
| homeostatic | 9dpa | 70.89267665 | 92.8496372 | 81.87115693 | 0.389023089 |
| homeostatic | 9dpa | 253.7893482 | 248.0508109 | 250.9200796 | -0.036810428 |
| homeostatic | 9dpa | 113.238531 | 119.8459568 | 116.5422439 | 0.082212646 |
| homeostatic | 9dpa | 44.48535406 | 40.87780764 | 42.68158085 | -0.116319623 |
| homeostatic | 9dpa | 211.721259 | 219.3164983 | 215.5188786 | 0.05169304 |
| homeostatic | 9dpa | 25.0441871 | 32.72610195 | 28.88514453 | 0.385286207 |
| homeostatic | 9dpa | 21.76026118 | 24.88568817 | 23.32297467 | 0.189994321 |
| homeostatic | 9dpa | 29.30918722 | 31.49538535 | 30.40228629 | 0.104839855 |
| homeostatic | 9dpa | 105.0088486 | 99.85696772 | 102.4329082 | -0.070767937 |
| homeostatic | 9dpa | 25.7710681 | 28.06806629 | 26.91956719 | 0.117341167 |
| homeostatic | 9dpa | 35.52565512 | 46.13927367 | 40.83246439 | 0.377736264 |
| homeostatic | 9dpa | 42.06684896 | 28.11273242 | 35.08979069 | -0.581326631 |
| homeostatic | 9dpa | 26249.95197 | 25798.20216 | 26024.07707 | -0.024956353 |
| homeostatic | 9dpa | 44.08451088 | 31.47231812 | 37.7784145 | -0.486386139 |
| homeostatic | 9dpa | 634.6290675 | 644.3022419 | 639.4656547 | 0.023121856 |
| homeostatic | 9dpa | 23.50448401 | 25.39831682 | 24.45140041 | 0.089836332 |

| | | | | | |
|---|---|---|---|---|---|
| homeostatic | 9dpa | 116.3002214 | 110.7934362 | 113.5468288 | -0.070921188 |
| homeostatic | 9dpa | 62.15717603 | 67.4402946 | 64.79873532 | 0.120544582 |
| homeostatic | 9dpa | 26.97473147 | 29.0265109 | 28.00062119 | 0.103768346 |
| homeostatic | 9dpa | 2486.483712 | 2464.54821 | 2475.515961 | -0.011680307 |
| homeostatic | 9dpa | 17.49836711 | 23.00803317 | 20.25320014 | 0.392812834 |
| homeostatic | 9dpa | 24.9515817 | 20.32070878 | 22.63614524 | -0.295906689 |
| homeostatic | 9dpa | 16.4146086 | 24.53644403 | 20.47552631 | 0.579963702 |
| homeostatic | 9dpa | 52.82661516 | 68.85503102 | 60.84082309 | 0.381963761 |
| homeostatic | 9dpa | 18.09921186 | 14.81343212 | 16.45632199 | -0.294305869 |
| homeostatic | 9dpa | 26.32215949 | 20.27861687 | 23.30038818 | -0.378339329 |
| homeostatic | 9dpa | 79.68864696 | 77.2743042 | 78.48147558 | -0.040624743 |
| homeostatic | 9dpa | 40.05148932 | 37.81410071 | 38.93279502 | -0.079345554 |
| homeostatic | 9dpa | 57.97274707 | 70.84268917 | 64.40771812 | 0.289154262 |
| homeostatic | 9dpa | 109.8366426 | 127.0605536 | 118.4485981 | 0.208982347 |
| homeostatic | 9dpa | 200.134779 | 191.83645 | 195.9856145 | -0.061842354 |
| homeostatic | 9dpa | 34.22899526 | 44.34158263 | 39.28528894 | 0.373432729 |
| homeostatic | 9dpa | 38.81922229 | 41.22916735 | 40.02419482 | 0.088078818 |
| homeostatic | 9dpa | 31.73880114 | 29.37734596 | 30.55807355 | -0.111685475 |
| homeostatic | 9dpa | 30.27341055 | 24.76448733 | 27.51894894 | -0.289053666 |
| homeostatic | 9dpa | 90714.73244 | 89162.17027 | 89938.45136 | -0.024888876 |
| homeostatic | 9dpa | 98.24210924 | 116.9615284 | 107.6018188 | 0.251334047 |
| homeostatic | 9dpa | 46.33363199 | 43.73696779 | 45.03529989 | -0.07581047 |
| homeostatic | 9dpa | 46.33363199 | 43.73696779 | 45.03529989 | -0.07581047 |
| homeostatic | 9dpa | 8158.701834 | 8526.877637 | 8342.789736 | 0.063608334 |
| homeostatic | 9dpa | 115.784506 | 119.3070669 | 117.5457865 | 0.040644926 |
| homeostatic | 9dpa | 43.11126819 | 41.00948364 | 42.06037592 | -0.058109409 |
| homeostatic | 9dpa | 192.7176133 | 200.1929104 | 196.4552619 | 0.056592106 |
| homeostatic | 9dpa | 39.24628414 | 34.07359255 | 36.65993835 | -0.202844117 |
| homeostatic | 9dpa | 143.2066372 | 147.8928003 | 145.5497188 | 0.042763064 |
| homeostatic | 9dpa | 152.551855 | 155.9760415 | 154.2639483 | 0.037141859 |
| homeostatic | 9dpa | 17.92289351 | 23.14635088 | 20.5346222 | 0.368649399 |
| homeostatic | 9dpa | 901.9150653 | 918.854882 | 910.3849737 | 0.028681467 |
| homeostatic | 9dpa | 115.6562834 | 112.2133914 | 113.9348374 | -0.045420964 |
| homeostatic | 9dpa | 155.3583789 | 149.4784791 | 152.418429 | -0.060206219 |
| homeostatic | 9dpa | 311.2189898 | 306.6611605 | 308.9400752 | -0.027764674 |
| homeostatic | 9dpa | 141.7256723 | 150.4109054 | 146.0682888 | 0.088704438 |
| homeostatic | 9dpa | 61.56127474 | 85.93639974 | 73.74883724 | 0.481043136 |
| homeostatic | 9dpa | 53.33148954 | 41.18595998 | 47.25872476 | -0.372558126 |
| homeostatic | 9dpa | 147.520131 | 171.0171587 | 159.2686449 | 0.213382663 |
| homeostatic | 9dpa | 31.90537191 | 26.41173492 | 29.15855341 | -0.272349607 |
| homeostatic | 9dpa | 28.72960662 | 20.57425651 | 24.65193157 | -0.481767455 |
| homeostatic | 9dpa | 84.03307381 | 88.82281416 | 86.42794399 | 0.076162178 |
| homeostatic | 9dpa | 87.35705938 | 91.10815057 | 89.23260498 | 0.061848965 |
| homeostatic | 9dpa | 12.47189982 | 18.58842784 | 15.53016383 | 0.576620528 |
| homeostatic | 9dpa | 55.12408024 | 49.12828821 | 52.12618423 | -0.161514709 |

| | | | | | |
|---|---|---|---|---|---|
| homeostatic | 9dpa | 73.33422631 | 76.61341668 | 74.9738215 | 0.059757536 |
| homeostatic | 9dpa | 21.95162198 | 15.57677887 | 18.76420043 | -0.494777388 |
| homeostatic | 9dpa | 86.56871411 | 91.14091861 | 88.85481636 | 0.070227578 |
| homeostatic | 9dpa | 103.1376388 | 110.9092226 | 107.0234307 | 0.104056721 |
| homeostatic | 9dpa | 40.25661203 | 48.77369372 | 44.51515287 | 0.276450891 |
| homeostatic | 9dpa | 54.02319796 | 36.29468944 | 45.1589437 | -0.574168646 |
| homeostatic | 9dpa | 595.5775515 | 569.4477184 | 582.512635 | -0.064968092 |
| homeostatic | 9dpa | 188.5921741 | 183.0888617 | 185.8405179 | -0.041347613 |
| homeostatic | 9dpa | 29.37179068 | 37.87526837 | 33.62352953 | 0.368211848 |
| homeostatic | 9dpa | 51.05932069 | 49.09015959 | 50.07474014 | -0.059475864 |
| homeostatic | 9dpa | 76.2736725 | 79.96769775 | 78.12068512 | 0.069378969 |
| homeostatic | 9dpa | 27.70507741 | 38.56718503 | 33.13613122 | 0.477508745 |
| homeostatic | 9dpa | 146.8338733 | 141.9281237 | 144.3809985 | -0.044123714 |
| homeostatic | 9dpa | 376.141724 | 367.6392485 | 371.8904863 | -0.035141451 |
| homeostatic | 9dpa | 172.3500527 | 178.418776 | 175.3844144 | 0.048887409 |
| homeostatic | 9dpa | 154.5769507 | 158.6577276 | 156.6173391 | 0.030649822 |
| homeostatic | 9dpa | 49.63087333 | 52.03025275 | 50.83056304 | 0.07512346 |
| homeostatic | 9dpa | 194.0407436 | 183.4277507 | 188.7342471 | -0.079628183 |
| homeostatic | 9dpa | 205.1769933 | 201.7746282 | 203.4758107 | -0.020646627 |
| homeostatic | 9dpa | 24.15464311 | 26.2334795 | 25.19406131 | 0.108068262 |
| homeostatic | 9dpa | 413.5531311 | 404.1603193 | 408.8567252 | -0.033282519 |
| homeostatic | 9dpa | 35.52772996 | 41.20490095 | 38.36631545 | 0.21363846 |
| homeostatic | 9dpa | 66.56010846 | 51.36208272 | 58.96109559 | -0.375240728 |
| homeostatic | 9dpa | 50.24110895 | 43.48296284 | 46.86203589 | -0.208678718 |
| homeostatic | 9dpa | 1821.580713 | 1886.831899 | 1854.206306 | 0.051352598 |
| homeostatic | 9dpa | 39.42315054 | 37.95839209 | 38.69077131 | -0.071723173 |
| homeostatic | 9dpa | 66.13345236 | 62.48711526 | 64.31028381 | -0.085580126 |
| homeostatic | 9dpa | 23.38481216 | 32.48794479 | 27.93637847 | 0.47463484 |
| homeostatic | 9dpa | 34.66705591 | 32.70198756 | 33.68452174 | -0.07212005 |
| homeostatic | 9dpa | 52.68659065 | 43.44646508 | 48.06652787 | -0.27789876 |
| homeostatic | 9dpa | 27.96173196 | 29.62045506 | 28.79109351 | 0.080912851 |
| homeostatic | 9dpa | 159.7182442 | 174.4278924 | 167.0730683 | 0.125746732 |
| homeostatic | 9dpa | 32.92624751 | 34.75051827 | 33.83838289 | 0.059644546 |
| homeostatic | 9dpa | 26.45842083 | 24.66577317 | 25.562097 | -0.104933672 |
| homeostatic | 9dpa | 20.04120522 | 22.61043071 | 21.32581797 | 0.163202196 |
| homeostatic | 9dpa | 83.50478539 | 56.22546484 | 69.86512511 | -0.570541496 |
| homeostatic | 9dpa | 49.9983798 | 45.83470811 | 47.91654396 | -0.116628139 |
| homeostatic | 9dpa | 36.74591205 | 32.10140522 | 34.42365864 | -0.193048441 |
| homeostatic | 9dpa | 142.2118876 | 134.1643384 | 138.188113 | -0.083831661 |
| homeostatic | 9dpa | 39.5983466 | 33.63839319 | 36.61836989 | -0.233171804 |
| homeostatic | 9dpa | 42.41998738 | 39.70136177 | 41.06067457 | -0.081087834 |
| homeostatic | 9dpa | 27.18472688 | 28.590287 | 27.88750694 | 0.081346931 |
| homeostatic | 9dpa | 246.1904123 | 242.6271247 | 244.4087685 | -0.021497864 |
| homeostatic | 9dpa | 237.2621046 | 230.9696319 | 234.1158682 | -0.033581649 |
| homeostatic | 9dpa | 40.14002158 | 35.07364216 | 37.60683187 | -0.19284915 |

| | | | | | |
|---|---|---|---|---|---|
| homeostatic | 9dpa | 134.7823886 | 140.8162114 | 137.7993 | 0.062426468 |
| homeostatic | 9dpa | 47.42587679 | 49.06091322 | 48.24339501 | 0.054568794 |
| homeostatic | 9dpa | 31.24377308 | 29.39534611 | 30.31955959 | -0.084138978 |
| homeostatic | 9dpa | 53.33346065 | 65.90497689 | 59.61921877 | 0.304287405 |
| homeostatic | 9dpa | 1750.503514 | 1720.163418 | 1735.333466 | -0.026198454 |
| homeostatic | 9dpa | 58.43940637 | 57.60963618 | 58.02452128 | -0.035288483 |
| homeostatic | 9dpa | 9773.353753 | 9582.787266 | 9678.07051 | -0.028286726 |
| homeostatic | 9dpa | 292.3445724 | 282.2487581 | 287.2966653 | -0.05052224 |
| homeostatic | 9dpa | 100.1435137 | 102.6278153 | 101.3856645 | 0.037682987 |
| homeostatic | 9dpa | 57.58515831 | 61.58749099 | 59.58632465 | 0.088317491 |
| homeostatic | 9dpa | 82.14231793 | 78.77643856 | 80.45937825 | -0.064750301 |
| homeostatic | 9dpa | 85.3373834 | 74.74348171 | 80.04043256 | -0.189366853 |
| homeostatic | 9dpa | 52.77117114 | 56.95549576 | 54.86333345 | 0.10137109 |
| homeostatic | 9dpa | 39.20536048 | 40.03468557 | 39.62002303 | 0.049264261 |
| homeostatic | 9dpa | 84.05185154 | 78.97174083 | 81.51179619 | -0.085396602 |
| homeostatic | 9dpa | 63.39676368 | 61.76960174 | 62.58318271 | -0.045283226 |
| homeostatic | 9dpa | 27.51636181 | 35.53553987 | 31.52595084 | 0.366821664 |
| homeostatic | 9dpa | 29.5055905 | 24.11131742 | 26.80845396 | -0.294215862 |
| homeostatic | 9dpa | 1230.007164 | 1205.529042 | 1217.768103 | -0.028020719 |
| homeostatic | 9dpa | 109.0767123 | 112.1099814 | 110.5933469 | 0.048660515 |
| homeostatic | 9dpa | 105.4460569 | 101.1667965 | 103.3064267 | -0.061114102 |
| homeostatic | 9dpa | 74.6092294 | 70.10488832 | 72.35705886 | -0.094806172 |
| homeostatic | 9dpa | 2772.030736 | 2804.280655 | 2788.155696 | 0.015926219 |
| homeostatic | 9dpa | 64.78056145 | 60.25355087 | 62.51705616 | -0.107411813 |
| homeostatic | 9dpa | 1408.680494 | 1393.020862 | 1400.850678 | -0.014024651 |
| homeostatic | 9dpa | 172.2765358 | 178.1584651 | 175.2175004 | 0.041124422 |
| homeostatic | 9dpa | 82.39842332 | 85.15361371 | 83.77601852 | 0.05106853 |
| homeostatic | 9dpa | 59.78676573 | 48.80762317 | 54.29719445 | -0.293131151 |
| homeostatic | 9dpa | 168.2096996 | 143.405064 | 155.8073818 | -0.231175145 |
| homeostatic | 9dpa | 20.65222808 | 26.43679958 | 23.54451383 | 0.356619469 |
| homeostatic | 9dpa | 24.23218898 | 35.90870023 | 30.07044461 | 0.567042144 |
| homeostatic | 9dpa | 141.1265597 | 150.6068998 | 145.8667297 | 0.095689453 |
| homeostatic | 9dpa | 467.0798348 | 481.5176005 | 474.2987176 | 0.041280817 |
| homeostatic | 9dpa | 72.81516954 | 89.04929857 | 80.93223406 | 0.290291874 |
| homeostatic | 9dpa | 25.7455274 | 24.20850798 | 24.97701769 | -0.071477511 |
| homeostatic | 9dpa | 134.847188 | 130.9201629 | 132.8836754 | -0.042500405 |
| homeostatic | 9dpa | 331.3806564 | 277.4187158 | 304.3996861 | -0.256700895 |
| homeostatic | 9dpa | 95.69180666 | 78.13714842 | 86.91447754 | -0.29281532 |
| homeostatic | 9dpa | 16.43215766 | 12.5804674 | 14.50631253 | -0.387427714 |
| homeostatic | 9dpa | 17.13793729 | 23.82889095 | 20.48341412 | 0.474243764 |
| homeostatic | 9dpa | 211.1836376 | 198.8667917 | 205.0252146 | -0.08620304 |
| homeostatic | 9dpa | 185.8471099 | 161.8185693 | 173.8328396 | -0.199182385 |
| homeostatic | 9dpa | 48.57908485 | 32.8375614 | 40.70832312 | -0.56488464 |
| homeostatic | 9dpa | 38.18273603 | 39.41197204 | 38.79735403 | 0.060342052 |
| homeostatic | 9dpa | 89.39544187 | 103.8232915 | 96.60936667 | 0.214948921 |

| | | | | | |
|---|---|---|---|---|---|
| homeostatic | 9dpa | 1044.403545 | 1056.14557 | 1050.274558 | 0.013957897 |
| homeostatic | 9dpa | 64.81983887 | 69.01108681 | 66.91546284 | 0.085668201 |
| homeostatic | 9dpa | 160.7973756 | 138.7808265 | 149.7891011 | -0.212872668 |
| homeostatic | 9dpa | 131.885153 | 140.0891673 | 135.9871602 | 0.088326482 |
| homeostatic | 9dpa | 115.7567159 | 141.1919011 | 128.4743085 | 0.286644638 |
| homeostatic | 9dpa | 17.72917888 | 12.64561121 | 15.18739505 | -0.487411154 |
| homeostatic | 9dpa | 33.78143246 | 42.04145001 | 37.91144123 | 0.315963008 |
| homeostatic | 9dpa | 46.51436583 | 44.43931155 | 45.47683869 | -0.065790422 |
| homeostatic | 9dpa | 27.73958834 | 19.77064027 | 23.75511431 | -0.4893234 |
| homeostatic | 9dpa | 84.70428395 | 87.69297825 | 86.1986311 | 0.047244103 |
| homeostatic | 9dpa | 24.0160244 | 25.32048832 | 24.66825636 | 0.080375991 |
| homeostatic | 9dpa | 91.3541204 | 106.0297613 | 98.69194086 | 0.213565329 |
| homeostatic | 9dpa | 22.69059515 | 27.36564574 | 25.02812044 | 0.275362604 |
| homeostatic | 9dpa | 42.68114143 | 35.44854846 | 39.06484495 | -0.268584929 |
| homeostatic | 9dpa | 93.75340894 | 95.9958421 | 94.87462552 | 0.038501118 |
| homeostatic | 9dpa | 28.33470839 | 39.02592929 | 33.68031884 | 0.463031999 |
| homeostatic | 9dpa | 1332.283843 | 1375.071882 | 1353.677863 | 0.04490895 |
| homeostatic | 9dpa | 29.30449332 | 40.35629026 | 34.83039179 | 0.462899536 |
| homeostatic | 9dpa | 23.47045266 | 24.85847917 | 24.16446591 | 0.096738531 |
| homeostatic | 9dpa | 30.91364409 | 36.39889014 | 33.65626711 | 0.231454806 |
| homeostatic | 9dpa | 38.94704308 | 36.3991559 | 37.67309949 | -0.084936792 |
| homeostatic | 9dpa | 49.70682023 | 43.42901831 | 46.56791927 | -0.196978273 |
| homeostatic | 9dpa | 1313.985179 | 1299.207107 | 1306.596143 | -0.016859892 |
| homeostatic | 9dpa | 92.62914605 | 93.85968136 | 93.24441371 | 0.033323777 |
| homeostatic | 9dpa | 18.78490697 | 20.69005817 | 19.73748257 | 0.137447028 |
| homeostatic | 9dpa | 95.8963951 | 74.46594786 | 85.18117148 | -0.364846121 |
| homeostatic | 9dpa | 175.3519333 | 179.0448773 | 177.1984053 | 0.035786912 |
| homeostatic | 9dpa | 4183.203739 | 4090.189586 | 4136.696662 | -0.032357859 |
| homeostatic | 9dpa | 32.4654705 | 26.9738971 | 29.7196838 | -0.267203726 |
| homeostatic | 9dpa | 133.1871627 | 115.9223685 | 124.5547656 | -0.199191385 |
| homeostatic | 9dpa | 136.9107348 | 119.6537594 | 128.2822471 | -0.193808354 |
| homeostatic | 9dpa | 509.0864169 | 503.0991016 | 506.0927592 | -0.020325019 |
| homeostatic | 9dpa | 116.7547387 | 90.09502819 | 103.4248834 | -0.374525386 |
| homeostatic | 9dpa | 102.001739 | 116.0899275 | 109.0458333 | 0.187133444 |
| homeostatic | 9dpa | 172.2249872 | 161.522079 | 166.8735331 | -0.092816941 |
| homeostatic | 9dpa | 113.2164041 | 116.7536726 | 114.9850383 | 0.051205644 |
| homeostatic | 9dpa | 134.1037266 | 98.99365495 | 116.5486908 | -0.437543288 |
| homeostatic | 9dpa | 296.9698526 | 250.4509431 | 273.7103979 | -0.245637924 |
| homeostatic | 9dpa | 36.82148623 | 38.69409303 | 37.75778963 | 0.06981134 |
| homeostatic | 9dpa | 103.9120135 | 99.07002319 | 101.4910183 | -0.071958535 |
| homeostatic | 9dpa | 119.8840347 | 123.9659939 | 121.9250143 | 0.039520432 |
| homeostatic | 9dpa | 244.8837008 | 250.3333892 | 247.608545 | 0.034720515 |
| homeostatic | 9dpa | 20.81591057 | 17.15438322 | 18.9851469 | -0.283335667 |
| homeostatic | 9dpa | 235.9867414 | 221.0048478 | 228.4957946 | -0.092644658 |
| homeostatic | 9dpa | 4009.085109 | 3956.202352 | 3982.64373 | -0.018424887 |

| | | | | | |
|---|---|---|---|---|---|
| homeostatic | 9dpa | 27.69028164 | 20.02976767 | 23.86002466 | -0.464973242 |
| homeostatic | 9dpa | 288.1966935 | 280.4199362 | 284.3083148 | -0.037322374 |
| homeostatic | 9dpa | 74.45004778 | 71.35682417 | 72.90343597 | -0.068917609 |
| homeostatic | 9dpa | 70.8426596 | 74.73582335 | 72.78924147 | 0.074161493 |
| homeostatic | 9dpa | 23.15672243 | 19.26345946 | 21.21009094 | -0.263791109 |
| homeostatic | 9dpa | 106.5757834 | 103.3334562 | 104.9546198 | -0.045126867 |
| homeostatic | 9dpa | 61.50644923 | 67.35002542 | 64.42823732 | 0.130329443 |
| homeostatic | 9dpa | 29.81739243 | 31.09176568 | 30.45457905 | 0.059916598 |
| homeostatic | 9dpa | 424.6189082 | 438.4846264 | 431.5517673 | 0.047982964 |
| homeostatic | 9dpa | 61.49998102 | 60.17352207 | 60.83675155 | -0.04288632 |
| homeostatic | 9dpa | 66.22812642 | 70.46870473 | 68.34841557 | 0.085049651 |
| homeostatic | 9dpa | 52.35666477 | 59.32552831 | 55.84109654 | 0.17865034 |
| homeostatic | 9dpa | 68.20374868 | 64.41293282 | 66.30834075 | -0.091047088 |
| homeostatic | 9dpa | 99.01440179 | 96.08374925 | 97.54907552 | -0.036283213 |
| homeostatic | 9dpa | 43.49290834 | 31.52637037 | 37.50963936 | -0.464647274 |
| homeostatic | 9dpa | 25.42360677 | 22.78598913 | 24.10479795 | -0.161975999 |
| homeostatic | 9dpa | 34.22028573 | 50.37233495 | 42.29631034 | 0.557482025 |
| homeostatic | 9dpa | 91.39716113 | 93.82087517 | 92.60901815 | 0.046490961 |
| homeostatic | 9dpa | 22.42818882 | 20.84149851 | 21.63484366 | -0.100899905 |
| homeostatic | 9dpa | 20.22511864 | 27.89834215 | 24.0617304 | 0.464598212 |
| homeostatic | 9dpa | 25.01302261 | 20.24833578 | 22.63067919 | -0.304578427 |
| homeostatic | 9dpa | 21.17378874 | 16.52262322 | 18.84820598 | -0.353715163 |
| homeostatic | 9dpa | 29.42469938 | 35.57062563 | 32.49766251 | 0.275466497 |
| homeostatic | 9dpa | 1825.429617 | 1806.50055 | 1815.965084 | -0.014824426 |
| homeostatic | 9dpa | 48.08791931 | 44.05337529 | 46.0706473 | -0.123859033 |
| homeostatic | 9dpa | 36.3523302 | 32.69106854 | 34.52169937 | -0.15234174 |
| homeostatic | 9dpa | 310.3450569 | 330.6859633 | 320.5155101 | 0.089943461 |
| homeostatic | 9dpa | 45.87986286 | 55.19640191 | 50.53813238 | 0.267310593 |
| homeostatic | 9dpa | 120.3187092 | 116.2275777 | 118.2731435 | -0.055050568 |
| homeostatic | 9dpa | 23.16603528 | 19.06733022 | 21.11668275 | -0.279168166 |
| homeostatic | 9dpa | 70.56555504 | 67.47979192 | 69.02267348 | -0.072324762 |
| homeostatic | 9dpa | 47.34312735 | 60.92973951 | 54.13643343 | 0.363036001 |
| homeostatic | 9dpa | 144.933008 | 165.6772005 | 155.3051042 | 0.193916931 |
| homeostatic | 9dpa | 16.889031 | 24.83447087 | 20.86175094 | 0.556696845 |
| homeostatic | 9dpa | 39.66197786 | 41.61421798 | 40.63809792 | 0.067582356 |
| homeostatic | 9dpa | 69.81705819 | 66.38695723 | 68.10200771 | -0.070555091 |
| homeostatic | 9dpa | 23.6253011 | 17.07204599 | 20.34867355 | -0.467894445 |
| homeostatic | 9dpa | 74.52151595 | 86.33497024 | 80.42824309 | 0.21169242 |
| homeostatic | 9dpa | 295.5166036 | 250.638482 | 273.0775428 | -0.237582024 |
| homeostatic | 9dpa | 28.47760866 | 36.58960843 | 32.53360854 | 0.361062088 |
| homeostatic | 9dpa | 68.62874476 | 71.73693544 | 70.1828401 | 0.060603774 |
| homeostatic | 9dpa | 75.70945384 | 73.13272781 | 74.42109083 | -0.04646311 |
| homeostatic | 9dpa | 48.56003721 | 44.81182004 | 46.68592863 | -0.119005399 |
| homeostatic | 9dpa | 110.6481205 | 114.6610218 | 112.6545712 | 0.056813742 |
| homeostatic | 9dpa | 99.48697056 | 94.68425927 | 97.08561491 | -0.068724944 |

| | | | | | |
|---|---|---|---|---|---|
| homeostatic | 9dpa | 92.10026706 | 99.27779445 | 95.68903075 | 0.108239834 |
| homeostatic | 9dpa | 82.58940003 | 72.42929532 | 77.50934767 | -0.191088993 |
| homeostatic | 9dpa | 276.4658868 | 295.0963655 | 285.7811262 | 0.093542975 |
| homeostatic | 9dpa | 58.73661881 | 54.94571917 | 56.84116899 | -0.091576379 |
| homeostatic | 9dpa | 83.27453008 | 71.69821498 | 77.48637253 | -0.216198749 |
| homeostatic | 9dpa | 609.0530712 | 587.1157364 | 598.0844038 | -0.051094269 |
| homeostatic | 9dpa | 119.7299198 | 109.6441905 | 114.6870552 | -0.129202444 |
| homeostatic | 9dpa | 10.56828066 | 14.71440759 | 12.64134412 | 0.480343556 |
| homeostatic | 9dpa | 43.9283848 | 41.770967 | 42.8496759 | -0.082799186 |
| homeostatic | 9dpa | 20.41108678 | 23.51887551 | 21.96498115 | 0.203449807 |
| homeostatic | 9dpa | 21.82582468 | 32.06821003 | 26.94701735 | 0.554670188 |
| homeostatic | 9dpa | 262.5375955 | 271.4204686 | 266.9790321 | 0.046454491 |
| homeostatic | 9dpa | 139.6888807 | 138.1516389 | 138.9202598 | -0.022824634 |
| homeostatic | 9dpa | 22.36525114 | 20.49417676 | 21.42971395 | -0.131096746 |
| homeostatic | 9dpa | 53.91504533 | 52.48451216 | 53.19977875 | -0.042100906 |
| homeostatic | 9dpa | 172.0255333 | 180.052233 | 176.0388832 | 0.063486537 |
| homeostatic | 9dpa | 126.6528253 | 132.739646 | 129.6962357 | 0.062398763 |
| homeostatic | 9dpa | 51.95887972 | 50.37610444 | 51.16749208 | -0.036134808 |
| homeostatic | 9dpa | 80.54022949 | 97.7855003 | 89.1628649 | 0.279875291 |
| homeostatic | 9dpa | 26.11427502 | 38.32516158 | 32.2197183 | 0.553609785 |
| homeostatic | 9dpa | 19.67304809 | 27.07694571 | 23.3749969 | 0.460330802 |
| homeostatic | 9dpa | 37.66314659 | 48.20119918 | 42.93217289 | 0.355780203 |
| homeostatic | 9dpa | 394.4312593 | 389.1161494 | 391.7737044 | -0.020220049 |
| homeostatic | 9dpa | 56.18417567 | 48.30680664 | 52.24549116 | -0.218726871 |
| homeostatic | 9dpa | 1090.797607 | 1125.689004 | 1108.243305 | 0.044903856 |
| homeostatic | 9dpa | 19.1533856 | 28.11273242 | 23.63305901 | 0.553187539 |
| homeostatic | 9dpa | 131.7753309 | 114.5602012 | 123.167766 | -0.20121734 |
| homeostatic | 9dpa | 131.7753309 | 114.5602012 | 123.167766 | -0.20121734 |
| homeostatic | 9dpa | 131.7753309 | 114.5602012 | 123.167766 | -0.20121734 |
| homeostatic | 9dpa | 131.7753309 | 114.5602012 | 123.167766 | -0.20121734 |
| homeostatic | 9dpa | 94.88781421 | 97.17475155 | 96.03128288 | 0.033750763 |
| homeostatic | 9dpa | 19.02420939 | 16.83438915 | 17.92929927 | -0.167329552 |
| homeostatic | 9dpa | 18.49180972 | 23.60986669 | 21.0508382 | 0.354786036 |
| homeostatic | 9dpa | 27.28228085 | 40.01590578 | 33.64909331 | 0.552263332 |
| homeostatic | 9dpa | 67.23650267 | 71.53662737 | 69.38656502 | 0.088695256 |
| homeostatic | 9dpa | 611.5646253 | 633.9645534 | 622.7645894 | 0.051317477 |
| homeostatic | 9dpa | 55.00457961 | 73.05725277 | 64.03091619 | 0.409496659 |
| homeostatic | 9dpa | 12.20271039 | 17.87970349 | 15.04120694 | 0.552909677 |
| homeostatic | 9dpa | 28.52680326 | 39.22762647 | 33.87721486 | 0.459055771 |
| homeostatic | 9dpa | 22.0404175 | 25.86033062 | 23.95037406 | 0.227944614 |
| homeostatic | 9dpa | 44.70192634 | 61.61350922 | 53.15771778 | 0.462494084 |
| homeostatic | 9dpa | 76.38364423 | 63.18248169 | 69.78306296 | -0.272400999 |
| homeostatic | 9dpa | 1105.065507 | 1122.575548 | 1113.820528 | 0.020791197 |
| homeostatic | 9dpa | 115.1921733 | 93.52515029 | 104.3586618 | -0.300671855 |
| homeostatic | 9dpa | 83.35616136 | 94.93106896 | 89.14361516 | 0.188325656 |

| | | | | | |
|---|---|---|---|---|---|
| homeostatic | 9dpa | 39.45270406 | 32.47672346 | 35.96471376 | -0.279170885 |
| homeostatic | 9dpa | 443.6344816 | 448.3957638 | 446.0151227 | 0.015821728 |
| homeostatic | 9dpa | 55.94174492 | 72.03150911 | 63.98662701 | 0.364741832 |
| homeostatic | 9dpa | 186.1590673 | 162.9877269 | 174.5733971 | -0.191920621 |
| homeostatic | 9dpa | 51.61965235 | 54.63511388 | 53.12738312 | 0.077216408 |
| homeostatic | 9dpa | 13.01178036 | 8.883315598 | 10.94754798 | -0.551265225 |
| homeostatic | 9dpa | 80.82318703 | 87.64103349 | 84.23211026 | 0.119174818 |
| homeostatic | 9dpa | 18.52530397 | 22.42780972 | 20.47655685 | 0.275154437 |
| homeostatic | 9dpa | 36.24673741 | 41.1061835 | 38.67646046 | 0.182142991 |
| homeostatic | 9dpa | 195.8955113 | 186.4066853 | 191.1510983 | -0.071009598 |
| homeostatic | 9dpa | 193.8572286 | 185.8938728 | 189.8755507 | -0.062498704 |
| homeostatic | 9dpa | 24.07375168 | 25.29685771 | 24.68530469 | 0.075753363 |
| homeostatic | 9dpa | 18.4917134 | 25.33288399 | 21.9122987 | 0.454946459 |
| homeostatic | 9dpa | 68.76294115 | 72.08177606 | 70.42235861 | 0.063438252 |
| homeostatic | 9dpa | 65.54101289 | 64.1333309 | 64.8371719 | -0.037113092 |
| homeostatic | 9dpa | 60.22054553 | 63.28681702 | 61.75368128 | 0.069027567 |
| homeostatic | 9dpa | 18.53540831 | 23.64241391 | 21.08891111 | 0.349078588 |
| homeostatic | 9dpa | 277.0494364 | 287.7811442 | 282.4152903 | 0.054949524 |
| homeostatic | 9dpa | 28.98137205 | 33.36723419 | 31.17430312 | 0.202450944 |
| homeostatic | 9dpa | 132.0934629 | 108.630722 | 120.3620925 | -0.281445984 |
| homeostatic | 9dpa | 113.2347866 | 115.6675034 | 114.451145 | 0.031769196 |
| homeostatic | 9dpa | 22.50298235 | 25.50502036 | 24.00400136 | 0.177592597 |
| homeostatic | 9dpa | 389.442544 | 401.2669934 | 395.3547687 | 0.042087319 |
| homeostatic | 9dpa | 35.0789587 | 33.68845567 | 34.38370718 | -0.066685589 |
| homeostatic | 9dpa | 37.43860321 | 38.69599148 | 38.06729735 | 0.04133432 |
| homeostatic | 9dpa | 28.92865816 | 19.79710333 | 24.36288075 | -0.547939408 |
| homeostatic | 9dpa | 80.95267362 | 98.01030868 | 89.48149115 | 0.275558469 |
| homeostatic | 9dpa | 30.2819338 | 23.80129309 | 27.04161344 | -0.347239072 |
| homeostatic | 9dpa | 108.9841208 | 113.3697637 | 111.1769422 | 0.049607134 |
| homeostatic | 9dpa | 113.7708819 | 117.7549355 | 115.7629087 | 0.049349275 |
| homeostatic | 9dpa | 345.6609187 | 334.5404655 | 340.1006921 | -0.044457504 |
| homeostatic | 9dpa | 44.1535995 | 30.23890546 | 37.19625248 | -0.546312862 |
| homeostatic | 9dpa | 61.56547129 | 58.20400639 | 59.88473884 | -0.07913282 |
| homeostatic | 9dpa | 169.779795 | 161.5528553 | 165.6663251 | -0.06986198 |
| homeostatic | 9dpa | 1702.861115 | 1643.216663 | 1673.038889 | -0.051812564 |
| homeostatic | 9dpa | 637.3823753 | 645.4429212 | 641.4126483 | 0.021295485 |
| homeostatic | 9dpa | 131.6028209 | 138.2090511 | 134.905936 | 0.071345379 |
| homeostatic | 9dpa | 680.8481518 | 666.3324536 | 673.5903027 | -0.028573631 |
| homeostatic | 9dpa | 67.01246724 | 62.78718144 | 64.89982434 | -0.095620313 |
| homeostatic | 9dpa | 31.70992526 | 30.69114485 | 31.20053505 | -0.048520369 |
| homeostatic | 9dpa | 2834.799392 | 2801.420402 | 2818.109897 | -0.016899503 |
| homeostatic | 9dpa | 64.25829368 | 62.97082343 | 63.61455856 | -0.033066459 |
| homeostatic | 9dpa | 272.4995728 | 290.8135955 | 281.6565842 | 0.095514305 |
| homeostatic | 9dpa | 89.15323977 | 101.6842506 | 95.41874519 | 0.189937636 |
| homeostatic | 9dpa | 42.1329724 | 36.89152881 | 39.51225061 | -0.194013823 |

| | | | | | |
|---|---|---|---|---|---|
| homeostatic | 9dpa | 100.0557007 | 115.5927531 | 107.8242269 | 0.207863382 |
| homeostatic | 9dpa | 79.78585848 | 82.12967303 | 80.95776575 | 0.039846091 |
| homeostatic | 9dpa | 44.73935068 | 32.61639744 | 38.67787406 | -0.457361123 |
| homeostatic | 9dpa | 47.60752963 | 46.43734949 | 47.02243956 | -0.041143529 |
| homeostatic | 9dpa | 56.34349759 | 62.37762222 | 59.36055991 | 0.143866705 |
| homeostatic | 9dpa | 31.18833133 | 42.47096848 | 36.82964991 | 0.445647891 |
| homeostatic | 9dpa | 31.18833133 | 42.47096848 | 36.82964991 | 0.445647891 |
| homeostatic | 9dpa | 1828.271525 | 1866.664834 | 1847.46818 | 0.030776969 |
| homeostatic | 9dpa | 91.71730861 | 71.25831746 | 81.48781303 | -0.363431954 |
| homeostatic | 9dpa | 29.48076157 | 33.49417993 | 31.48747075 | 0.187428406 |
| homeostatic | 9dpa | 51.33487283 | 53.48441508 | 52.40964396 | 0.043419738 |
| homeostatic | 9dpa | 27.82137051 | 40.57075985 | 34.19606518 | 0.544216764 |
| homeostatic | 9dpa | 35.52022519 | 25.9726747 | 30.74644994 | -0.451644266 |
| homeostatic | 9dpa | 225.1344504 | 222.6501925 | 223.8923214 | -0.021697128 |
| homeostatic | 9dpa | 33.00679377 | 35.55384778 | 34.28032077 | 0.114504229 |
| homeostatic | 9dpa | 41.83025192 | 38.29389117 | 40.06207154 | -0.120348963 |
| homeostatic | 9dpa | 71.48696782 | 81.44846417 | 76.467716 | 0.188316358 |
| homeostatic | 9dpa | 177.3941611 | 175.416795 | 176.405478 | -0.023233902 |
| homeostatic | 9dpa | 276.9328883 | 283.7346409 | 280.3337646 | 0.031245683 |
| homeostatic | 9dpa | 58.37851304 | 51.73808641 | 55.05829973 | -0.175356647 |
| homeostatic | 9dpa | 31.84668407 | 34.43665443 | 33.14166925 | 0.111173147 |
| homeostatic | 9dpa | 19.27066328 | 28.11503514 | 23.69284921 | 0.54391644 |
| homeostatic | 9dpa | 16.78571529 | 18.61800323 | 17.70185926 | 0.142262976 |
| homeostatic | 9dpa | 31.02856445 | 32.28176391 | 31.65516418 | 0.050840494 |
| homeostatic | 9dpa | 12.75737904 | 18.60458978 | 15.68098441 | 0.544394146 |
| homeostatic | 9dpa | 14.05035007 | 10.9114993 | 12.48092468 | -0.362535058 |
| homeostatic | 9dpa | 35.15809042 | 25.77689771 | 30.46749407 | -0.446538751 |
| homeostatic | 9dpa | 269.9014626 | 258.0222921 | 263.9618773 | -0.067256654 |
| homeostatic | 9dpa | 31320.07361 | 30525.77715 | 30922.92538 | -0.037028496 |
| homeostatic | 9dpa | 47.51150787 | 57.15084968 | 52.33117877 | 0.2664799 |
| homeostatic | 9dpa | 154.7424447 | 178.4632243 | 166.6028345 | 0.205678222 |
| homeostatic | 9dpa | 80.80429574 | 86.65659592 | 83.73044583 | 0.104125794 |
| homeostatic | 9dpa | 19.58210143 | 15.25616535 | 17.41913339 | -0.355394474 |
| homeostatic | 9dpa | 62.26891086 | 66.26326155 | 64.2660862 | 0.089387491 |
| homeostatic | 9dpa | 49.72096864 | 52.54376436 | 51.1323665 | 0.086746679 |
| homeostatic | 9dpa | 89.22687245 | 92.96579465 | 91.09633355 | 0.06090829 |
| homeostatic | 9dpa | 29.03987369 | 21.20568536 | 25.12277953 | -0.455128403 |
| homeostatic | 9dpa | 14.31958813 | 19.65546327 | 16.9875257 | 0.455515402 |
| homeostatic | 9dpa | 73.73847716 | 78.67690044 | 76.2076888 | 0.088311442 |
| homeostatic | 9dpa | 19.81636636 | 22.83576866 | 21.32606751 | 0.201725097 |
| homeostatic | 9dpa | 77.37685804 | 81.1269072 | 79.25188262 | 0.066858141 |
| homeostatic | 9dpa | 256.2908366 | 245.0764632 | 250.6836499 | -0.066514854 |
| homeostatic | 9dpa | 29.49764685 | 23.13201203 | 26.31482944 | -0.347312384 |
| homeostatic | 9dpa | 36.22426361 | 34.27136548 | 35.24781454 | -0.078007555 |
| homeostatic | 9dpa | 38.495945 | 52.7345098 | 45.6152274 | 0.452908377 |

| | | | | | |
|---|---|---|---|---|---|
| homeostatic | 9dpa | 48.11461973 | 49.4887221 | 48.80167092 | 0.044658971 |
| homeostatic | 9dpa | 38.18029223 | 41.69635163 | 39.93832193 | 0.129367561 |
| homeostatic | 9dpa | 353.3405445 | 364.9873108 | 359.1639276 | 0.048397519 |
| homeostatic | 9dpa | 75.22065324 | 70.60967242 | 72.91516283 | -0.091311536 |
| homeostatic | 9dpa | 11.40676191 | 16.58393359 | 13.99534775 | 0.541436288 |
| homeostatic | 9dpa | 56.16184675 | 41.26861105 | 48.7152289 | -0.443783309 |
| homeostatic | 9dpa | 33.0657075 | 38.30159114 | 35.68364932 | 0.207125764 |
| homeostatic | 9dpa | 298.4678509 | 290.4899202 | 294.4788856 | -0.040200882 |
| homeostatic | 9dpa | 31.47989131 | 35.48486265 | 33.48237698 | 0.173094796 |
| homeostatic | 9dpa | 35.25215239 | 37.56946124 | 36.41080681 | 0.09285297 |
| homeostatic | 9dpa | 57.80953233 | 74.15244562 | 65.98098897 | 0.358911074 |
| homeostatic | 9dpa | 94.88363026 | 88.83538936 | 91.85950981 | -0.089613666 |
| homeostatic | 9dpa | 113.686817 | 78.24026194 | 95.96353946 | -0.539176601 |
| homeostatic | 9dpa | 236.2118825 | 233.5704471 | 234.8911648 | -0.020068354 |
| homeostatic | 9dpa | 666.5273042 | 682.0890483 | 674.3081763 | 0.031499385 |
| homeostatic | 9dpa | 50.82102082 | 47.12585598 | 48.9734384 | -0.111214775 |
| homeostatic | 9dpa | 26.04202136 | 24.32773594 | 25.18487865 | -0.105747826 |
| homeostatic | 9dpa | 142.7468788 | 146.3418737 | 144.5443762 | 0.042356091 |
| homeostatic | 9dpa | 23.49609839 | 25.51855973 | 24.50732906 | 0.105951303 |
| homeostatic | 9dpa | 69.65736749 | 84.51285314 | 77.08511032 | 0.278717563 |
| homeostatic | 9dpa | 62.1491955 | 75.21574293 | 68.68246922 | 0.274332937 |
| homeostatic | 9dpa | 24.06399781 | 32.81581365 | 28.43990573 | 0.44686881 |
| homeostatic | 9dpa | 288.0885038 | 252.8218823 | 270.4551931 | -0.188218533 |
| homeostatic | 9dpa | 53.59027757 | 51.49599974 | 52.54313866 | -0.067405483 |
| homeostatic | 9dpa | 36.78026184 | 38.12059589 | 37.45042887 | 0.045531578 |
| homeostatic | 9dpa | 80.65542144 | 85.74322271 | 83.19932208 | 0.085789218 |
| homeostatic | 9dpa | 23.01797107 | 29.51418292 | 26.266077 | 0.35738037 |
| homeostatic | 9dpa | 87.88531672 | 72.96831944 | 80.42681808 | -0.269382733 |
| homeostatic | 9dpa | 34.37965185 | 46.79103572 | 40.58534378 | 0.444030194 |
| homeostatic | 9dpa | 194.9713089 | 221.6284619 | 208.2998854 | 0.183802925 |
| homeostatic | 9dpa | 25.83292352 | 20.27944129 | 23.05618241 | -0.348872836 |
| homeostatic | 9dpa | 723.9616247 | 732.7219104 | 728.3417675 | 0.017145746 |
| homeostatic | 9dpa | 75.12656296 | 58.66605232 | 66.89630764 | -0.357208649 |
| homeostatic | 9dpa | 52.24704122 | 59.42714529 | 55.83709325 | 0.186266561 |
| homeostatic | 9dpa | 113.3585027 | 111.1481008 | 112.2533017 | -0.023178874 |
| homeostatic | 9dpa | 29.30230675 | 33.64657851 | 31.47444263 | 0.195474853 |
| homeostatic | 9dpa | 46.41944251 | 36.43422639 | 41.42683445 | -0.35060494 |
| homeostatic | 9dpa | 35.23685738 | 37.01435311 | 36.12560524 | 0.079584839 |
| homeostatic | 9dpa | 254.2278667 | 201.1330758 | 227.6804713 | -0.337773555 |
| homeostatic | 9dpa | 278.028939 | 288.4641594 | 283.2465492 | 0.050185095 |
| homeostatic | 9dpa | 61.95109158 | 50.86590213 | 56.40849685 | -0.285477245 |
| homeostatic | 9dpa | 38.49857107 | 48.84306695 | 43.67081901 | 0.344222402 |
| homeostatic | 9dpa | 52.58139065 | 46.05937079 | 49.32038072 | -0.19170539 |
| homeostatic | 9dpa | 46.56079642 | 53.60258909 | 50.08169276 | 0.20200794 |
| homeostatic | 9dpa | 34.850938 | 25.47074855 | 30.16084328 | -0.452850231 |

| | | | | | |
|---|---|---|---|---|---|
| homeostatic | 9dpa | 47.03589417 | 38.63348102 | 42.83468759 | -0.285167002 |
| homeostatic | 9dpa | 40.70441019 | 35.6187373 | 38.16157374 | -0.192414413 |
| homeostatic | 9dpa | 37.27904734 | 31.01312904 | 34.14608819 | -0.262561271 |
| homeostatic | 9dpa | 24.4517945 | 20.59292092 | 22.52235771 | -0.24647562 |
| homeostatic | 9dpa | 1431.762268 | 1411.912522 | 1421.837395 | -0.019484823 |
| homeostatic | 9dpa | 273.5664246 | 232.3770939 | 252.9717592 | -0.235558214 |
| homeostatic | 9dpa | 65.93416226 | 58.0626354 | 61.99839883 | -0.182554799 |
| homeostatic | 9dpa | 73.89140578 | 51.01561244 | 62.45350911 | -0.53450421 |
| homeostatic | 9dpa | 2678.91796 | 2640.146112 | 2659.532036 | -0.021577302 |
| homeostatic | 9dpa | 44.72033642 | 47.33009351 | 46.02521497 | 0.083843049 |
| homeostatic | 9dpa | 25.23831844 | 28.69586486 | 26.96709165 | 0.188719784 |
| homeostatic | 9dpa | 1780.678666 | 1744.35786 | 1762.518263 | -0.030219095 |
| homeostatic | 9dpa | 113.3851333 | 116.5931607 | 114.989147 | 0.042869113 |
| homeostatic | 9dpa | 96.47525192 | 115.8324492 | 106.1538506 | 0.263502467 |
| homeostatic | 9dpa | 19.15806702 | 13.22952114 | 16.19379408 | -0.534694451 |
| homeostatic | 9dpa | 3219.547998 | 3269.774483 | 3244.66124 | 0.021779282 |
| homeostatic | 9dpa | 46.77274822 | 48.87739725 | 47.82507274 | 0.057365423 |
| homeostatic | 9dpa | 1261.589476 | 1243.183698 | 1252.386587 | -0.01984033 |
| homeostatic | 9dpa | 561.535393 | 545.3466376 | 553.4410153 | -0.043262058 |
| homeostatic | 9dpa | 24.23218898 | 19.09063804 | 21.66141351 | -0.343306187 |
| homeostatic | 9dpa | 39.04243044 | 40.57564708 | 39.80903876 | 0.043155743 |
| homeostatic | 9dpa | 29.09077977 | 35.02850562 | 32.0596427 | 0.266238702 |
| homeostatic | 9dpa | 18.08636765 | 24.8460116 | 21.46618963 | 0.458363093 |
| homeostatic | 9dpa | 29.54953645 | 23.18911385 | 26.36932515 | -0.34832801 |
| homeostatic | 9dpa | 151.9841105 | 112.3780739 | 132.1810922 | -0.435780958 |
| homeostatic | 9dpa | 142.6419141 | 152.9692757 | 147.8055949 | 0.099373896 |
| homeostatic | 9dpa | 71.48308484 | 56.02988285 | 63.75648385 | -0.351269225 |
| homeostatic | 9dpa | 164.2359628 | 154.8671878 | 159.5515753 | -0.083265939 |
| homeostatic | 9dpa | 96.68012507 | 91.83116823 | 94.25564665 | -0.069941024 |
| homeostatic | 9dpa | 29.26990586 | 27.52512018 | 28.39751302 | -0.095873318 |
| homeostatic | 9dpa | 89.12896505 | 107.9703744 | 98.54966971 | 0.275883354 |
| homeostatic | 9dpa | 34.06680754 | 32.83967172 | 33.45323963 | -0.046870334 |
| homeostatic | 9dpa | 13.70344685 | 15.16800132 | 14.43572408 | 0.151846336 |
| homeostatic | 9dpa | 13.70344685 | 15.16800132 | 14.43572408 | 0.151846336 |
| homeostatic | 9dpa | 78.71534227 | 68.83798362 | 73.77666294 | -0.194836945 |
| homeostatic | 9dpa | 1848.282888 | 1894.983179 | 1871.633034 | 0.035447566 |
| homeostatic | 9dpa | 18.27293652 | 15.27479724 | 16.77386688 | -0.25985285 |
| homeostatic | 9dpa | 36.52867351 | 34.75441661 | 35.64154506 | -0.056235764 |
| homeostatic | 9dpa | 197.4721854 | 190.9415363 | 194.2068609 | -0.045977466 |
| homeostatic | 9dpa | 83.71439582 | 79.22980241 | 81.47209911 | -0.075637491 |
| homeostatic | 9dpa | 631.6083351 | 594.1962422 | 612.9022886 | -0.089026414 |
| homeostatic | 9dpa | 109.8017067 | 96.23392018 | 103.0178134 | -0.190062453 |
| homeostatic | 9dpa | 374.6918946 | 367.7626666 | 371.2272806 | -0.031355377 |
| homeostatic | 9dpa | 46.67878499 | 36.89975625 | 41.78927062 | -0.337913751 |
| homeostatic | 9dpa | 102.1288198 | 89.77410553 | 95.95146269 | -0.185036534 |

| | | | | | |
|---|---|---|---|---|---|
| homeostatic | 9dpa | 23.13259684 | 24.92035536 | 24.0264761 | 0.114869706 |
| homeostatic | 9dpa | 622.970955 | 613.0417528 | 618.0063539 | -0.021105982 |
| homeostatic | 9dpa | 324.6786514 | 337.1730934 | 330.9258724 | 0.053172944 |
| homeostatic | 9dpa | 113.3588063 | 93.67257086 | 103.5156886 | -0.273992097 |
| homeostatic | 9dpa | 69.4250251 | 54.47866946 | 61.95184728 | -0.3503563 |
| homeostatic | 9dpa | 70.48316161 | 68.43977202 | 69.46146681 | -0.043793616 |
| homeostatic | 9dpa | 22.45522235 | 24.51638021 | 23.48580128 | 0.125904756 |
| homeostatic | 9dpa | 41.55813846 | 30.688377 | 36.12325773 | -0.437728065 |
| homeostatic | 9dpa | 252.2016891 | 267.4933778 | 259.8475334 | 0.082127052 |
| homeostatic | 9dpa | 20.33383173 | 22.31377895 | 21.32380534 | 0.121931968 |
| homeostatic | 9dpa | 50.3841269 | 48.86371502 | 49.62392096 | -0.040582924 |
| homeostatic | 9dpa | 13.07604414 | 18.86149648 | 15.96877031 | 0.529813895 |
| homeostatic | 9dpa | 32.94485192 | 39.59491118 | 36.26988155 | 0.262799342 |
| homeostatic | 9dpa | 168.4659288 | 116.8424704 | 142.6541996 | -0.528135857 |
| homeostatic | 9dpa | 14.80566706 | 17.9690317 | 16.38734938 | 0.278883298 |
| homeostatic | 9dpa | 160.2281672 | 165.5271722 | 162.8776697 | 0.050528888 |
| homeostatic | 9dpa | 36.29210394 | 45.74614757 | 41.01912576 | 0.334405858 |
| homeostatic | 9dpa | 111.2656777 | 101.4498706 | 106.3577741 | -0.130763659 |
| homeostatic | 9dpa | 16.15725418 | 22.05227097 | 19.10476257 | 0.449235226 |
| homeostatic | 9dpa | 24.21919007 | 21.3726985 | 22.79594428 | -0.184776703 |
| homeostatic | 9dpa | 2447.017092 | 2464.800947 | 2455.909019 | 0.011987133 |
| homeostatic | 9dpa | 210.4652268 | 227.8627024 | 219.1639646 | 0.113811189 |
| homeostatic | 9dpa | 59.53178217 | 85.82302075 | 72.67740146 | 0.527147923 |
| homeostatic | 9dpa | 208.9607125 | 184.4727365 | 196.7167245 | -0.179547212 |
| homeostatic | 9dpa | 39.69885415 | 31.39675137 | 35.54780276 | -0.338141049 |
| homeostatic | 9dpa | 23.35984293 | 31.65217398 | 27.50600845 | 0.43773967 |
| homeostatic | 9dpa | 32.63234247 | 47.01204833 | 39.8221954 | 0.526631873 |
| homeostatic | 9dpa | 201.3984437 | 194.7879259 | 198.0931848 | -0.042433082 |
| homeostatic | 9dpa | 44.80677988 | 51.05308657 | 47.92993322 | 0.192327578 |
| homeostatic | 9dpa | 48.30102118 | 61.60538394 | 54.95320256 | 0.351143795 |
| homeostatic | 9dpa | 25.70690593 | 17.84626041 | 21.77658317 | -0.526655856 |
| homeostatic | 9dpa | 166.2120028 | 161.3142534 | 163.7631281 | -0.048603939 |
| homeostatic | 9dpa | 67.9350204 | 50.08318717 | 59.00910378 | -0.439789828 |
| homeostatic | 9dpa | 40.601238 | 43.6705212 | 42.1358796 | 0.096962614 |
| homeostatic | 9dpa | 84.89672657 | 96.90448283 | 90.9006047 | 0.189519381 |
| homeostatic | 9dpa | 54.07278706 | 58.01028473 | 56.04153589 | 0.105935595 |
| homeostatic | 9dpa | 60.14664014 | 72.49489131 | 66.32076573 | 0.268060074 |
| homeostatic | 9dpa | 54.14598944 | 39.95391838 | 47.04995391 | -0.438436266 |
| homeostatic | 9dpa | 45.83312348 | 57.83079371 | 51.8319586 | 0.335714987 |
| homeostatic | 9dpa | 31.35139596 | 35.25113486 | 33.30126541 | 0.168607806 |
| homeostatic | 9dpa | 258.949423 | 269.5830407 | 264.2662319 | 0.05725447 |
| homeostatic | 9dpa | 152.1207112 | 144.6548048 | 148.387758 | -0.075400477 |
| homeostatic | 9dpa | 18.26543316 | 26.31551866 | 22.29047591 | 0.52582335 |
| homeostatic | 9dpa | 2970.918643 | 2911.189206 | 2941.053924 | -0.028688895 |
| homeostatic | 9dpa | 22.19620549 | 23.92908941 | 23.06264745 | 0.091048567 |

| | | | | | |
|---|---|---|---|---|---|
| homeostatic | 9dpa | 19.61842821 | 28.25243011 | 23.93542916 | 0.525269375 |
| homeostatic | 9dpa | 159.362121 | 163.3352635 | 161.3486923 | 0.03440817 |
| homeostatic | 9dpa | 942.5126438 | 950.4636672 | 946.4881555 | 0.01380556 |
| homeostatic | 9dpa | 1578.219634 | 1542.506017 | 1560.362826 | -0.032415802 |
| homeostatic | 9dpa | 65.5254128 | 68.19755155 | 66.86148217 | 0.052157525 |
| homeostatic | 9dpa | 61.20786623 | 69.36604639 | 65.28695631 | 0.180200301 |
| homeostatic | 9dpa | 64.89592766 | 61.52479264 | 63.21036015 | -0.075354799 |
| homeostatic | 9dpa | 18.34830435 | 26.38072146 | 22.36451291 | 0.524792228 |
| homeostatic | 9dpa | 55.21440403 | 58.91454604 | 57.06447503 | 0.093250677 |
| homeostatic | 9dpa | 51.82440204 | 42.99176352 | 47.40808278 | -0.269493587 |
| homeostatic | 9dpa | 291.320594 | 286.3917081 | 288.856151 | -0.022080946 |
| homeostatic | 9dpa | 179.2778383 | 166.2921922 | 172.7850153 | -0.106815345 |
| homeostatic | 9dpa | 76.07802638 | 82.54370385 | 79.31086511 | 0.118046841 |
| homeostatic | 9dpa | 26.90935136 | 36.44450027 | 31.67692581 | 0.436691788 |
| homeostatic | 9dpa | 53.9593351 | 52.45807564 | 53.20870537 | -0.043203077 |
| homeostatic | 9dpa | 22.03243328 | 26.26799155 | 24.15021241 | 0.25550171 |
| homeostatic | 9dpa | 92.87713491 | 64.62757504 | 78.75235498 | -0.523388754 |
| homeostatic | 9dpa | 55.83753919 | 53.57617645 | 54.70685782 | -0.055685303 |
| homeostatic | 9dpa | 16338.93399 | 16688.05253 | 16513.49326 | 0.030561319 |
| homeostatic | 9dpa | 49.20150467 | 47.77406716 | 48.48778591 | -0.037794428 |
| homeostatic | 9dpa | 65.02282462 | 62.37471447 | 63.69876954 | -0.056206227 |
| homeostatic | 9dpa | 217.1459452 | 208.9631196 | 213.0545324 | -0.056092591 |
| homeostatic | 9dpa | 133.0706034 | 136.0070879 | 134.5388456 | 0.035644489 |
| homeostatic | 9dpa | 57.89213934 | 60.16145117 | 59.02679526 | 0.055279922 |
| homeostatic | 9dpa | 995.0032976 | 981.2541602 | 988.1287289 | -0.018496733 |
| homeostatic | 9dpa | 29.55075376 | 20.55853038 | 25.05464207 | -0.523577184 |
| homeostatic | 9dpa | 122.9437744 | 126.3390783 | 124.6414264 | 0.044143353 |
| homeostatic | 9dpa | 39.5326123 | 41.8551908 | 40.69390155 | 0.079291468 |
| homeostatic | 9dpa | 30.50258106 | 25.90564584 | 28.20411345 | -0.230393391 |
| homeostatic | 9dpa | 37.03416463 | 34.02238744 | 35.52827604 | -0.115221391 |
| homeostatic | 9dpa | 793.5871128 | 770.3064308 | 781.9467718 | -0.043137282 |
| homeostatic | 9dpa | 234.4322159 | 221.5874346 | 228.0098252 | -0.082603418 |
| homeostatic | 9dpa | 360.2817051 | 363.636242 | 361.9589736 | 0.014957968 |
| homeostatic | 9dpa | 199.7333497 | 211.3794314 | 205.5563905 | 0.079030887 |
| homeostatic | 9dpa | 11.09337308 | 15.93465809 | 13.51401558 | 0.52397121 |
| homeostatic | 9dpa | 85.92705273 | 76.28863081 | 81.10784177 | -0.170524707 |
| homeostatic | 9dpa | 122.6743574 | 116.3591042 | 119.5167308 | -0.080638044 |
| homeostatic | 9dpa | 29.18341956 | 36.74552837 | 32.96447396 | 0.334050534 |
| homeostatic | 9dpa | 49.98664804 | 47.8611174 | 48.92388272 | -0.06903896 |
| homeostatic | 9dpa | 53.32337844 | 58.65125301 | 55.98731573 | 0.13512581 |
| homeostatic | 9dpa | 46.24894512 | 49.25520678 | 47.75207595 | 0.096767436 |
| homeostatic | 9dpa | 101.3366417 | 103.5340315 | 102.4353366 | 0.032299282 |
| homeostatic | 9dpa | 91.45747443 | 72.05466095 | 81.75606769 | -0.343820878 |
| homeostatic | 9dpa | 36.76958714 | 49.49028359 | 43.12993536 | 0.429534105 |
| homeostatic | 9dpa | 134.4755569 | 161.8389367 | 148.1572468 | 0.266755026 |

| | | | | | |
|---|---|---|---|---|---|
| homeostatic | 9dpa | 4240.200493 | 4197.632942 | 4218.916718 | -0.015063358 |
| homeostatic | 9dpa | 37.355562 | 30.99159053 | 34.17357627 | -0.270923265 |
| homeostatic | 9dpa | 147.8983164 | 154.4273879 | 151.1628522 | 0.061447756 |
| homeostatic | 9dpa | 36.09967298 | 34.66274974 | 35.38121136 | -0.071424314 |
| homeostatic | 9dpa | 49.67070049 | 43.41952021 | 46.54511035 | -0.19608674 |
| homeostatic | 9dpa | 80.44826735 | 78.52638251 | 79.48732493 | -0.040894404 |
| homeostatic | 9dpa | 1109.647489 | 1084.406999 | 1097.027244 | -0.032309915 |
| homeostatic | 9dpa | 286.1846273 | 264.5331361 | 275.3588817 | -0.113234185 |
| homeostatic | 9dpa | 38.00421114 | 39.94681167 | 38.9755114 | 0.057972238 |
| homeostatic | 9dpa | 439.4845767 | 445.3147373 | 442.399657 | 0.021942358 |
| homeostatic | 9dpa | 98.92978103 | 102.7716004 | 100.8506907 | 0.05243486 |
| homeostatic | 9dpa | 16.63191472 | 11.61273191 | 14.12232331 | -0.521330516 |
| homeostatic | 9dpa | 20.8374052 | 24.796945 | 22.8171751 | 0.25208189 |
| homeostatic | 9dpa | 822.4027344 | 807.2841096 | 814.843422 | -0.026807992 |
| homeostatic | 9dpa | 151.9914965 | 158.1280631 | 155.0597798 | 0.057599894 |
| homeostatic | 9dpa | 135.8149348 | 130.7650961 | 133.2900154 | -0.058014437 |
| homeostatic | 9dpa | 26.60014495 | 19.70908997 | 23.15461746 | -0.433172076 |
| homeostatic | 9dpa | 111.4545815 | 97.97373772 | 104.7141596 | -0.186743873 |
| homeostatic | 9dpa | 79.78707595 | 84.74604899 | 82.26656247 | 0.086687143 |
| homeostatic | 9dpa | 33.39959797 | 31.86394754 | 32.63177275 | -0.066117806 |
| homeostatic | 9dpa | 402.7294719 | 407.7580431 | 405.2437575 | 0.016575672 |
| homeostatic | 9dpa | 1452.331793 | 1428.356374 | 1440.344083 | -0.023652023 |
| homeostatic | 9dpa | 64.69641819 | 81.81074237 | 73.25358028 | 0.338531994 |
| homeostatic | 9dpa | 14.21659192 | 9.922140854 | 12.06936639 | -0.519508716 |
| homeostatic | 9dpa | 79.15925308 | 81.41161321 | 80.28543314 | 0.03252024 |
| homeostatic | 9dpa | 149.1852312 | 144.7706084 | 146.9779198 | -0.043613134 |
| homeostatic | 9dpa | 25.54361625 | 20.12845048 | 22.83603336 | -0.341561237 |
| homeostatic | 9dpa | 437.4232053 | 445.2855575 | 441.3543814 | 0.026006773 |
| homeostatic | 9dpa | 56.69437794 | 51.86044647 | 54.27741221 | -0.128335842 |
| homeostatic | 9dpa | 31.80358954 | 23.54228941 | 27.67293948 | -0.431152031 |
| homeostatic | 9dpa | 229.5991061 | 233.7009948 | 231.6500504 | 0.023019745 |
| homeostatic | 9dpa | 213.1726416 | 216.559095 | 214.8658683 | 0.018085455 |
| homeostatic | 9dpa | 112.6783125 | 108.9461915 | 110.812252 | -0.044278845 |
| homeostatic | 9dpa | 710.2712964 | 704.185051 | 707.2281737 | -0.011145021 |
| homeostatic | 9dpa | 24.96008943 | 17.43431415 | 21.19720179 | -0.517034923 |
| homeostatic | 9dpa | 285.3908484 | 287.4276339 | 286.4092412 | 0.015698728 |
| homeostatic | 9dpa | 74.29205745 | 63.83581968 | 69.06393857 | -0.21987899 |
| homeostatic | 9dpa | 34.73147305 | 46.73649157 | 40.73398231 | 0.428474773 |
| homeostatic | 9dpa | 41.71734735 | 59.67706855 | 50.69720795 | 0.516067079 |
| homeostatic | 9dpa | 128.3736959 | 135.3320879 | 131.8528919 | 0.071193668 |
| homeostatic | 9dpa | 120.6265002 | 105.9318623 | 113.2791813 | -0.187459733 |
| homeostatic | 9dpa | 45.52710907 | 44.30245688 | 44.91478298 | -0.045147331 |
| homeostatic | 9dpa | 54.14057229 | 52.17596559 | 53.15826894 | -0.052997512 |
| homeostatic | 9dpa | 56.38089038 | 53.7105674 | 55.04572889 | -0.072401981 |
| homeostatic | 9dpa | 20.34954561 | 25.65442803 | 23.00198682 | 0.332809936 |

| | | | | | |
|---|---|---|---|---|---|
| homeostatic | 9dpa | 8933.375201 | 9058.709581 | 8996.042391 | 0.020343426 |
| homeostatic | 9dpa | 63.87678603 | 72.11606405 | 67.99642504 | 0.175697519 |
| homeostatic | 9dpa | 54.7837191 | 69.40611906 | 62.09491908 | 0.341088487 |
| homeostatic | 9dpa | 194.8122053 | 168.3027268 | 181.5574661 | -0.211863124 |
| homeostatic | 9dpa | 54.92308219 | 48.50375413 | 51.71341816 | -0.181935828 |
| homeostatic | 9dpa | 119.8827155 | 115.096337 | 117.4895263 | -0.061895292 |
| homeostatic | 9dpa | 54.64761142 | 40.50544398 | 47.5765277 | -0.430673967 |
| homeostatic | 9dpa | 253.0983251 | 261.1944783 | 257.1464017 | 0.047396145 |
| homeostatic | 9dpa | 32.91140599 | 35.4833737 | 34.19738985 | 0.10661975 |
| homeostatic | 9dpa | 16.67289467 | 20.86325414 | 18.7680744 | 0.32424508 |
| homeostatic | 9dpa | 223.9711566 | 165.8803747 | 194.9257656 | -0.433315974 |
| homeostatic | 9dpa | 76.51399217 | 75.02159792 | 75.76779505 | -0.041966536 |
| homeostatic | 9dpa | 42.18592844 | 33.37237836 | 37.7791534 | -0.338708366 |
| homeostatic | 9dpa | 37.2815835 | 29.56079486 | 33.42118918 | -0.333823492 |
| homeostatic | 9dpa | 16.66732034 | 12.28933508 | 14.47832771 | -0.43750788 |
| homeostatic | 9dpa | 111.5518799 | 117.8921055 | 114.7219927 | 0.08058295 |
| homeostatic | 9dpa | 436.9235797 | 377.987709 | 407.4556444 | -0.208910554 |
| homeostatic | 9dpa | 48.78875223 | 51.06192653 | 49.92533938 | 0.063822997 |
| homeostatic | 9dpa | 42.63534942 | 45.64019556 | 44.13777249 | 0.101745638 |
| homeostatic | 9dpa | 20.55615657 | 14.35912687 | 17.45764172 | -0.514190305 |
| homeostatic | 9dpa | 37.20739754 | 47.033033 | 42.12021527 | 0.33812226 |
| homeostatic | 9dpa | 17.7784164 | 13.13088629 | 15.45465135 | -0.435166728 |
| homeostatic | 9dpa | 1550.662488 | 1527.942283 | 1539.302386 | -0.021111652 |
| homeostatic | 9dpa | 107.2615083 | 120.821982 | 114.0417452 | 0.172211713 |
| homeostatic | 9dpa | 22.32215107 | 30.09144931 | 26.20680019 | 0.431456421 |
| homeostatic | 9dpa | 145.1922947 | 119.4675894 | 132.3299421 | -0.282018786 |
| homeostatic | 9dpa | 56.75413685 | 54.09092878 | 55.42253281 | -0.066405764 |
| homeostatic | 9dpa | 18.45602879 | 22.03704177 | 20.24653528 | 0.258152886 |
| homeostatic | 9dpa | 19.8150578 | 26.74305671 | 23.27905725 | 0.430345023 |
| homeostatic | 9dpa | 57170.60376 | 58481.21417 | 57825.90897 | 0.032699546 |
| homeostatic | 9dpa | 78.49056928 | 77.11751517 | 77.80404222 | -0.027294519 |
| homeostatic | 9dpa | 1822.828447 | 1846.060589 | 1834.444518 | 0.017653481 |
| homeostatic | 9dpa | 27.83082042 | 29.6625181 | 28.74666926 | 0.074454939 |
| homeostatic | 9dpa | 20.24261648 | 27.40400807 | 23.82331228 | 0.437112013 |
| homeostatic | 9dpa | 635.6696883 | 646.1839276 | 640.926808 | 0.023621806 |
| homeostatic | 9dpa | 66.28881269 | 65.31957012 | 65.8041914 | -0.028848479 |
| homeostatic | 9dpa | 26.70851569 | 35.93496188 | 31.32173879 | 0.428126106 |
| homeostatic | 9dpa | 42.75034849 | 53.86231173 | 48.30633011 | 0.333898794 |
| homeostatic | 9dpa | 200.4056042 | 195.2540387 | 197.8298215 | -0.038574379 |
| homeostatic | 9dpa | 46.50979307 | 66.27675486 | 56.39327396 | 0.51092821 |
| homeostatic | 9dpa | 150.2181472 | 158.8770143 | 154.5475808 | 0.078874394 |
| homeostatic | 9dpa | 132.4824851 | 141.4428911 | 136.9626881 | 0.09244316 |
| homeostatic | 9dpa | 358.1807504 | 379.9015373 | 369.0411439 | 0.083127466 |
| homeostatic | 9dpa | 97.56432368 | 99.14937306 | 98.35684837 | 0.023732349 |
| homeostatic | 9dpa | 58.17670522 | 65.78058638 | 61.9786458 | 0.178703926 |

| | | | | | |
|---|---|---|---|---|---|
| homeostatic | 9dpa | 59.57227878 | 56.25588408 | 57.91408143 | -0.08592527 |
| homeostatic | 9dpa | 66.54768096 | 64.83813242 | 65.69290669 | -0.036871301 |
| homeostatic | 9dpa | 188.1675744 | 185.0997688 | 186.6336716 | -0.030221159 |
| homeostatic | 9dpa | 37.55374223 | 42.60349223 | 40.07861723 | 0.18290376 |
| homeostatic | 9dpa | 76.99474337 | 74.92192 | 75.95833169 | -0.034688837 |
| homeostatic | 9dpa | 25.91485605 | 18.19059156 | 22.05272381 | -0.510596966 |
| homeostatic | 9dpa | 30.98889789 | 34.64702644 | 32.81796216 | 0.163829012 |
| homeostatic | 9dpa | 538.1651424 | 568.0472878 | 553.1062151 | 0.076986213 |
| homeostatic | 9dpa | 13.25139356 | 18.88358979 | 16.06749167 | 0.510891212 |
| homeostatic | 9dpa | 37.76962888 | 28.17238108 | 32.97100498 | -0.424503919 |
| homeostatic | 9dpa | 318.9769992 | 334.3136661 | 326.6453326 | 0.068271099 |
| homeostatic | 9dpa | 120.8979843 | 123.1795258 | 122.038755 | 0.030279297 |
| homeostatic | 9dpa | 77.97653912 | 88.94134603 | 83.45894258 | 0.188840265 |
| homeostatic | 9dpa | 83.43451607 | 68.90259501 | 76.16855554 | -0.277626935 |
| homeostatic | 9dpa | 234.6906239 | 222.1088184 | 228.3997211 | -0.079985507 |
| homeostatic | 9dpa | 25.56105167 | 29.14181634 | 27.35143401 | 0.187249603 |
| homeostatic | 9dpa | 230.2461694 | 234.0457986 | 232.145984 | 0.017895948 |
| homeostatic | 9dpa | 38.51226027 | 35.71517956 | 37.11371991 | -0.107375765 |
| homeostatic | 9dpa | 2295.511285 | 2245.186169 | 2270.348727 | -0.032191003 |
| homeostatic | 9dpa | 535.9903427 | 541.9423549 | 538.9663488 | 0.015739234 |
| homeostatic | 9dpa | 39.80004669 | 53.20484806 | 46.50244737 | 0.419220028 |
| homeostatic | 9dpa | 430.8435781 | 417.4528409 | 424.1482095 | -0.045082856 |
| homeostatic | 9dpa | 123.1251126 | 119.6441531 | 121.3846328 | -0.036532598 |
| homeostatic | 9dpa | 82.21175489 | 72.88818044 | 77.54996767 | -0.17330859 |
| homeostatic | 9dpa | 71.2687782 | 81.4368313 | 76.35280475 | 0.193416707 |
| homeostatic | 9dpa | 98.95506805 | 95.37593336 | 97.16550071 | -0.058157505 |
| homeostatic | 9dpa | 195.675294 | 157.7862809 | 176.7307875 | -0.310369855 |
| homeostatic | 9dpa | 40.53934384 | 44.15334758 | 42.34634571 | 0.121422458 |
| homeostatic | 9dpa | 44.37117703 | 33.17318664 | 38.77218183 | -0.419796311 |
| homeostatic | 9dpa | 28.02005603 | 35.38044077 | 31.7002484 | 0.335228672 |
| homeostatic | 9dpa | 2312.435404 | 2287.680817 | 2300.058111 | -0.01547818 |
| homeostatic | 9dpa | 56.73376103 | 45.13555205 | 50.93465654 | -0.329033366 |
| homeostatic | 9dpa | 87.1711493 | 92.93343441 | 90.05229186 | 0.095589446 |
| homeostatic | 9dpa | 936.8161877 | 926.5418348 | 931.6790113 | -0.013499599 |
| homeostatic | 9dpa | 75.60562223 | 70.93617801 | 73.27090012 | -0.088580542 |
| homeostatic | 9dpa | 53.85678877 | 64.27355597 | 59.06517237 | 0.25530766 |
| homeostatic | 9dpa | 135.2335472 | 142.1432349 | 138.688391 | 0.069803092 |
| homeostatic | 9dpa | 278.5345557 | 273.9942511 | 276.2644034 | -0.02899328 |
| homeostatic | 9dpa | 85.80526742 | 67.97135838 | 76.8883129 | -0.337198551 |
| homeostatic | 9dpa | 28.0295152 | 33.32160011 | 30.67555765 | 0.253296499 |
| homeostatic | 9dpa | 292.5571256 | 296.4172357 | 294.4871807 | 0.021264992 |
| homeostatic | 9dpa | 376.0455727 | 383.5326938 | 379.7891333 | 0.027783848 |
| homeostatic | 9dpa | 73.41958994 | 65.11043558 | 69.26501276 | -0.173460265 |
| homeostatic | 9dpa | 326.3481888 | 319.0865223 | 322.7173556 | -0.033432283 |
| homeostatic | 9dpa | 390.4896952 | 384.6584044 | 387.5740498 | -0.017575777 |

| | | | | | |
|---|---|---|---|---|---|
| homeostatic | 9dpa | 14.73037694 | 10.39033907 | 12.56035801 | -0.506457787 |
| homeostatic | 9dpa | 63.66455908 | 55.72179261 | 59.69317584 | -0.193620919 |
| homeostatic | 9dpa | 119.7016162 | 100.1779691 | 109.9397927 | -0.257261974 |
| homeostatic | 9dpa | 69.90270981 | 65.55041916 | 67.72656449 | -0.100185177 |
| homeostatic | 9dpa | 24.58907598 | 29.16565346 | 26.87736472 | 0.245585339 |
| homeostatic | 9dpa | 47.85968897 | 45.24908944 | 46.55438921 | -0.083804667 |
| homeostatic | 9dpa | 40.01556899 | 37.91703081 | 38.9662999 | -0.072505516 |
| homeostatic | 9dpa | 120.1120836 | 122.6280719 | 121.3700777 | 0.035709413 |
| homeostatic | 9dpa | 37.35702109 | 47.0049496 | 42.18098534 | 0.33270057 |
| homeostatic | 9dpa | 2069.069594 | 2053.091048 | 2061.080321 | -0.009511111 |
| homeostatic | 9dpa | 30.5916099 | 28.91270306 | 29.75215648 | -0.078810763 |
| homeostatic | 9dpa | 84.23417571 | 79.90790052 | 82.07103811 | -0.078901977 |
| homeostatic | 9dpa | 31.47583848 | 29.43602557 | 30.45593202 | -0.101115313 |
| homeostatic | 9dpa | 80.94105191 | 68.0323236 | 74.48668775 | -0.249606449 |
| homeostatic | 9dpa | 140.6442594 | 146.7981372 | 143.7211983 | 0.060021087 |
| homeostatic | 9dpa | 26.04277663 | 23.02781875 | 24.53529769 | -0.179366642 |
| homeostatic | 9dpa | 58.62400315 | 41.34225356 | 49.98312835 | -0.503755233 |
| homeostatic | 9dpa | 9.737479679 | 13.80547092 | 11.7714753 | 0.505454463 |
| homeostatic | 9dpa | 853.9158445 | 894.4125721 | 874.1642083 | 0.066299145 |
| homeostatic | 9dpa | 176.9814162 | 173.7651775 | 175.3732969 | -0.029255099 |
| homeostatic | 9dpa | 89.39151286 | 84.09469975 | 86.7431063 | -0.083052536 |
| homeostatic | 9dpa | 136.7436348 | 115.080111 | 125.9118729 | -0.248386008 |
| homeostatic | 9dpa | 59.79812725 | 50.35238427 | 55.07525576 | -0.24642748 |
| homeostatic | 9dpa | 98.3198768 | 130.1909429 | 114.2554098 | 0.404789295 |
| homeostatic | 9dpa | 131.9779513 | 128.8497889 | 130.4138701 | -0.028849481 |
| homeostatic | 9dpa | 65.23077715 | 57.35531286 | 61.29304501 | -0.186409141 |
| homeostatic | 9dpa | 5736.898816 | 5598.674505 | 5667.786661 | -0.0352369 |
| homeostatic | 9dpa | 75.40928895 | 59.75192122 | 67.58060509 | -0.335388807 |
| homeostatic | 9dpa | 2663.108714 | 2680.104576 | 2671.606645 | 0.010754817 |
| homeostatic | 9dpa | 395.2046307 | 378.7907566 | 386.9976937 | -0.060146854 |
| homeostatic | 9dpa | 419.0636345 | 423.3386682 | 421.2011514 | 0.015644035 |
| homeostatic | 9dpa | 28.29798986 | 29.6563648 | 28.97717733 | 0.071025954 |
| homeostatic | 9dpa | 43.85346957 | 41.67033115 | 42.76190036 | -0.072997477 |
| homeostatic | 9dpa | 104.1434147 | 97.06468045 | 100.6040476 | -0.10535965 |
| homeostatic | 9dpa | 27.4483468 | 24.34979823 | 25.89907252 | -0.170250938 |
| homeostatic | 9dpa | 23.534252 | 20.57004655 | 22.05214927 | -0.192486832 |
| homeostatic | 9dpa | 197.2193652 | 213.6897168 | 205.454541 | 0.116935512 |
| homeostatic | 9dpa | 36.60813116 | 27.13604789 | 31.87208952 | -0.432396234 |
| homeostatic | 9dpa | 160.8205217 | 164.0651313 | 162.4428265 | 0.031816481 |
| homeostatic | 9dpa | 55.03767793 | 53.72989269 | 54.38378531 | -0.048919488 |
| homeostatic | 9dpa | 21.8208844 | 18.97431796 | 20.39760118 | -0.194837992 |
| homeostatic | 9dpa | 73.03055356 | 70.36858588 | 71.69956972 | -0.040802761 |
| homeostatic | 9dpa | 19.35123579 | 14.43377349 | 16.89250464 | -0.420371599 |
| homeostatic | 9dpa | 23.13660417 | 24.0973902 | 23.61699718 | 0.068015554 |
| homeostatic | 9dpa | 103.39534 | 106.7129589 | 105.0541494 | 0.037633207 |

| | | | | | |
|---|---|---|---|---|---|
| homeostatic | 9dpa | 28.76636065 | 38.3040169 | 33.53518878 | 0.412764256 |
| homeostatic | 9dpa | 27.26807694 | 25.5033113 | 26.38569412 | -0.084548196 |
| homeostatic | 9dpa | 91.66202374 | 90.45019441 | 91.05610907 | -0.025807556 |
| homeostatic | 9dpa | 151.1518112 | 147.1065712 | 149.1291912 | -0.03933859 |
| homeostatic | 9dpa | 53.79060595 | 67.67782557 | 60.73421576 | 0.331329728 |
| homeostatic | 9dpa | 227.5688998 | 223.3114215 | 225.4401606 | -0.031664644 |
| homeostatic | 9dpa | 803.9212551 | 790.188492 | 797.0548735 | -0.024669974 |
| homeostatic | 9dpa | 316.703195 | 341.5842194 | 329.1437072 | 0.108086077 |
| homeostatic | 9dpa | 27.47870922 | 20.63288492 | 24.05579707 | -0.41221723 |
| homeostatic | 9dpa | 28.44605978 | 30.89204476 | 29.66905227 | 0.114232604 |
| homeostatic | 9dpa | 28.44605978 | 30.89204476 | 29.66905227 | 0.114232604 |
| homeostatic | 9dpa | 28.44605978 | 30.89204476 | 29.66905227 | 0.114232604 |
| homeostatic | 9dpa | 28.44605978 | 30.89204476 | 29.66905227 | 0.114232604 |
| homeostatic | 9dpa | 31.62124553 | 28.01060773 | 29.81592663 | -0.171577009 |
| homeostatic | 9dpa | 230.9248294 | 232.7384687 | 231.8316491 | 0.013637825 |
| homeostatic | 9dpa | 32.32329842 | 31.32819582 | 31.82574712 | -0.054514281 |
| homeostatic | 9dpa | 152.4960569 | 149.8344985 | 151.1652777 | -0.028002046 |
| homeostatic | 9dpa | 30.61546715 | 25.94503329 | 28.28025022 | -0.23989014 |
| homeostatic | 9dpa | 144.3372819 | 151.1119554 | 147.7246186 | 0.066749192 |
| homeostatic | 9dpa | 47.38028612 | 39.99114902 | 43.68571757 | -0.245683635 |
| homeostatic | 9dpa | 74.50116816 | 78.37365845 | 76.43741331 | 0.066714641 |
| homeostatic | 9dpa | 33.07019783 | 32.02383432 | 32.54701608 | -0.05122974 |
| homeostatic | 9dpa | 124.8179739 | 104.6910495 | 114.7545117 | -0.254021504 |
| homeostatic | 9dpa | 178.8631866 | 182.8466647 | 180.8549256 | 0.034265306 |
| homeostatic | 9dpa | 59.56341734 | 64.70406555 | 62.13374145 | 0.113435457 |
| homeostatic | 9dpa | 989.2601846 | 997.9308498 | 993.5955172 | 0.015033813 |
| homeostatic | 9dpa | 16459.40696 | 16251.86034 | 16355.63365 | -0.018355719 |
| homeostatic | 9dpa | 41.06493044 | 39.45087667 | 40.25790355 | -0.053144033 |
| homeostatic | 9dpa | 2912.261698 | 2828.949531 | 2870.605615 | -0.042216224 |
| homeostatic | 9dpa | 84.09005766 | 79.09631112 | 81.59318439 | -0.080953237 |
| homeostatic | 9dpa | 32.14037423 | 34.44515782 | 33.29276603 | 0.105004603 |
| homeostatic | 9dpa | 105.0974577 | 100.3092688 | 102.7033632 | -0.062220949 |
| homeostatic | 9dpa | 37.88386138 | 53.48611343 | 45.6849874 | 0.49658386 |
| homeostatic | 9dpa | 37.88386138 | 53.48611343 | 45.6849874 | 0.49658386 |
| homeostatic | 9dpa | 19.74639365 | 27.87649097 | 23.81144231 | 0.496904753 |
| homeostatic | 9dpa | 51.40337131 | 53.37292173 | 52.38814652 | 0.049172724 |
| homeostatic | 9dpa | 37.66746488 | 43.15989173 | 40.41367831 | 0.194753516 |
| homeostatic | 9dpa | 1068.004614 | 1053.474258 | 1060.739436 | -0.02125441 |
| homeostatic | 9dpa | 126.4054601 | 123.2576104 | 124.8315353 | -0.039489136 |
| homeostatic | 9dpa | 33.43654522 | 35.26320788 | 34.34987655 | 0.070156764 |
| homeostatic | 9dpa | 90.42787803 | 86.04412956 | 88.23600379 | -0.072361413 |
| homeostatic | 9dpa | 632.1642903 | 660.7905665 | 646.4774284 | 0.065158992 |
| homeostatic | 9dpa | 272.7581264 | 275.9744443 | 274.3662853 | 0.019598038 |
| homeostatic | 9dpa | 230.8677933 | 222.2699183 | 226.5688558 | -0.055712894 |
| homeostatic | 9dpa | 67.49895586 | 65.39915491 | 66.44905539 | -0.028447789 |

| | | | | | |
|---|---|---|---|---|---|
| homeostatic | 9dpa | 38.01107107 | 33.5376452 | 35.77435813 | -0.182612578 |
| homeostatic | 9dpa | 51.40211077 | 40.74167157 | 46.07189117 | -0.336294921 |
| homeostatic | 9dpa | 95.7084854 | 107.8130168 | 101.7607511 | 0.171245096 |
| homeostatic | 9dpa | 12.24140303 | 17.240254 | 14.74082851 | 0.495888586 |
| homeostatic | 9dpa | 67.25221462 | 69.03099005 | 68.14160233 | 0.028706495 |
| homeostatic | 9dpa | 163.9878414 | 137.5632255 | 150.7755334 | -0.253691082 |
| homeostatic | 9dpa | 39.7822692 | 49.42154729 | 44.60190825 | 0.312757942 |
| homeostatic | 9dpa | 52.70290091 | 54.58339218 | 53.64314654 | 0.050669071 |
| homeostatic | 9dpa | 60.71223583 | 68.87956683 | 64.79590133 | 0.181184355 |
| homeostatic | 9dpa | 18.19286866 | 22.82910883 | 20.51098874 | 0.326105054 |
| homeostatic | 9dpa | 39.1408827 | 41.89527377 | 40.51807824 | 0.094359406 |
| homeostatic | 9dpa | 189.3369246 | 167.8100013 | 178.573463 | -0.174424739 |
| homeostatic | 9dpa | 21.17473593 | 26.6163555 | 23.89554572 | 0.329869377 |
| homeostatic | 9dpa | 634.3260107 | 643.4684154 | 638.897213 | 0.024034879 |
| homeostatic | 9dpa | 45.85044046 | 54.60373377 | 50.22708711 | 0.252296264 |
| homeostatic | 9dpa | 66.95044768 | 63.58431805 | 65.26738286 | -0.067880771 |
| homeostatic | 9dpa | 32.79740593 | 38.7191874 | 35.75829666 | 0.240198274 |
| homeostatic | 9dpa | 33.22005382 | 39.25579804 | 36.23792593 | 0.241608233 |
| homeostatic | 9dpa | 67.30042329 | 64.4718137 | 65.88611849 | -0.053965634 |
| homeostatic | 9dpa | 58.44803731 | 49.090591 | 53.76931416 | -0.25188008 |
| homeostatic | 9dpa | 138.9294028 | 133.1670142 | 136.0482085 | -0.058109207 |
| homeostatic | 9dpa | 16.23906654 | 20.51840787 | 18.37873721 | 0.334299385 |
| homeostatic | 9dpa | 24.71970057 | 23.73241898 | 24.22605978 | -0.066345107 |
| homeostatic | 9dpa | 63.16385046 | 58.23642405 | 60.70013725 | -0.118220566 |
| homeostatic | 9dpa | 43.8101203 | 49.90039737 | 46.85525883 | 0.186647989 |
| homeostatic | 9dpa | 65.64107025 | 63.3095576 | 64.47531392 | -0.050532158 |
| homeostatic | 9dpa | 24.73234473 | 18.5689174 | 21.65063106 | -0.413388566 |
| homeostatic | 9dpa | 108.8960835 | 103.1220904 | 106.0090869 | -0.082515756 |
| homeostatic | 9dpa | 47.89640002 | 45.41591146 | 46.65615574 | -0.079799375 |
| homeostatic | 9dpa | 175.1488765 | 169.7497713 | 172.4493239 | -0.045127992 |
| homeostatic | 9dpa | 141.1058844 | 138.1671912 | 139.6365378 | -0.02971704 |
| homeostatic | 9dpa | 398.9339294 | 405.0262543 | 401.9800919 | 0.021195349 |
| homeostatic | 9dpa | 29.32419247 | 28.07053411 | 28.69736329 | -0.062582689 |
| homeostatic | 9dpa | 286.0251671 | 281.284563 | 283.654865 | -0.019253093 |
| homeostatic | 9dpa | 197.4722635 | 202.477151 | 199.9747073 | 0.033890923 |
| homeostatic | 9dpa | 206.0775584 | 211.1303619 | 208.6039601 | 0.04019178 |
| homeostatic | 9dpa | 81.35978249 | 68.86515904 | 75.11247076 | -0.240387461 |
| homeostatic | 9dpa | 21.27034719 | 22.4925549 | 21.88145104 | 0.072014934 |
| homeostatic | 9dpa | 19.09388136 | 22.64409202 | 20.86898669 | 0.245761424 |
| homeostatic | 9dpa | 957.2983458 | 945.669832 | 951.4840889 | -0.017297249 |
| homeostatic | 9dpa | 41.13858285 | 34.49240069 | 37.81549177 | -0.252329457 |
| homeostatic | 9dpa | 1352.737912 | 1379.109835 | 1365.923874 | 0.029157606 |
| homeostatic | 9dpa | 35.8719443 | 28.83246416 | 32.35220423 | -0.313184694 |
| homeostatic | 9dpa | 50.8624223 | 49.00772093 | 49.93507161 | -0.04303387 |
| homeostatic | 9dpa | 53953.11311 | 52992.41538 | 53472.76424 | -0.025898184 |

| | | | | | |
|---|---|---|---|---|---|
| homeostatic | 9dpa | 21.53259267 | 23.59446353 | 22.5635281 | 0.122990492 |
| homeostatic | 9dpa | 32.40477915 | 38.1616072 | 35.28319318 | 0.23494058 |
| homeostatic | 9dpa | 36.15429091 | 30.62076596 | 33.38752844 | -0.238258438 |
| homeostatic | 9dpa | 381.7295511 | 405.3161726 | 393.5228618 | 0.086468567 |
| homeostatic | 9dpa | 16.35729536 | 12.11256255 | 14.23492895 | -0.433789032 |
| homeostatic | 9dpa | 8.874698462 | 12.4426155 | 10.65865698 | 0.48986725 |
| homeostatic | 9dpa | 33.93411598 | 45.01173478 | 39.47292538 | 0.406397157 |
| homeostatic | 9dpa | 20.97982307 | 19.03924748 | 20.00953528 | -0.13869338 |
| homeostatic | 9dpa | 42.4325059 | 44.45387192 | 43.44318891 | 0.071966162 |
| homeostatic | 9dpa | 53.82533911 | 63.94542006 | 58.88537958 | 0.247948555 |
| homeostatic | 9dpa | 27.24056229 | 20.53519319 | 23.88787774 | -0.406265148 |
| homeostatic | 9dpa | 27.30646902 | 34.09174703 | 30.69910803 | 0.318777147 |
| homeostatic | 9dpa | 147.4518298 | 154.6857751 | 151.0688025 | 0.069935733 |
| homeostatic | 9dpa | 127.6276066 | 131.4130698 | 129.5203382 | 0.0399294 |
| homeostatic | 9dpa | 72.57956245 | 64.5412485 | 68.56040547 | -0.169513886 |
| homeostatic | 9dpa | 67.83785925 | 54.42203329 | 61.12994627 | -0.317383853 |
| homeostatic | 9dpa | 440.4683385 | 444.3366826 | 442.4025105 | 0.014117385 |
| homeostatic | 9dpa | 34.5219999 | 33.46054775 | 33.99127383 | -0.038796408 |
| homeostatic | 9dpa | 47.41880697 | 44.72732124 | 46.07306411 | -0.086419112 |
| homeostatic | 9dpa | 44.54279552 | 37.74558139 | 41.14418845 | -0.241362403 |
| homeostatic | 9dpa | 80.95916473 | 83.50386735 | 82.23151604 | 0.04141363 |
| homeostatic | 9dpa | 12.99156231 | 18.19985343 | 15.59570787 | 0.48767646 |
| homeostatic | 9dpa | 188.930721 | 184.5304098 | 186.7305654 | -0.032328412 |
| homeostatic | 9dpa | 183.4886406 | 174.767028 | 179.1278343 | -0.067655695 |
| homeostatic | 9dpa | 31.79351257 | 33.75453465 | 32.77402361 | 0.093630106 |
| homeostatic | 9dpa | 169.8750191 | 164.8284593 | 167.3517392 | -0.041830587 |
| homeostatic | 9dpa | 672.994817 | 680.5627671 | 676.7787921 | 0.014996958 |
| homeostatic | 9dpa | 96.61048312 | 101.0859075 | 98.84819533 | 0.059474696 |
| homeostatic | 9dpa | 33.63132133 | 41.94858486 | 37.78995309 | 0.318496798 |
| homeostatic | 9dpa | 249.4410904 | 245.8832559 | 247.6621731 | -0.014974352 |
| homeostatic | 9dpa | 183.9813537 | 193.2192537 | 188.6003037 | 0.070917339 |
| homeostatic | 9dpa | 76.08452043 | 71.60619612 | 73.84535827 | -0.085039014 |
| homeostatic | 9dpa | 43.14529195 | 32.64763888 | 37.89646542 | -0.403577023 |
| homeostatic | 9dpa | 243.4670351 | 258.1671127 | 250.8170739 | 0.084584689 |
| homeostatic | 9dpa | 16.36044522 | 19.51931774 | 17.93988148 | 0.254042099 |
| homeostatic | 9dpa | 141.2310134 | 137.2304956 | 139.2307545 | -0.037175865 |
| homeostatic | 9dpa | 73.02950192 | 69.77593803 | 71.40271997 | -0.060455172 |
| homeostatic | 9dpa | 34.82596878 | 45.99263209 | 40.40930043 | 0.400729449 |
| homeostatic | 9dpa | 85.43730733 | 71.59314824 | 78.51522778 | -0.256150408 |
| homeostatic | 9dpa | 41.81644974 | 44.06289505 | 42.93967239 | 0.079530878 |
| homeostatic | 9dpa | 30.42444397 | 22.97569188 | 26.70006793 | -0.404547275 |
| homeostatic | 9dpa | 235.2126279 | 238.9731284 | 237.0928782 | 0.029818575 |
| homeostatic | 9dpa | 100.3181632 | 106.3773036 | 103.3477334 | 0.083253617 |
| homeostatic | 9dpa | 592.0049246 | 600.7599325 | 596.3824286 | 0.019770677 |
| homeostatic | 9dpa | 104.3207822 | 112.2458891 | 108.2833357 | 0.102234265 |

| | | | | | |
|---|---|---|---|---|---|
| homeostatic | 9dpa | 24.27698476 | 27.74536845 | 26.0111766 | 0.187625772 |
| homeostatic | 9dpa | 275.4030681 | 316.0343384 | 295.7187032 | 0.198632001 |
| homeostatic | 9dpa | 18.90027665 | 22.44708888 | 20.67368276 | 0.245161781 |
| homeostatic | 9dpa | 56.03535852 | 53.30074859 | 54.66805356 | -0.075593696 |
| homeostatic | 9dpa | 54.89659995 | 57.9173995 | 56.40699972 | 0.076781552 |
| homeostatic | 9dpa | 123.7609175 | 128.472102 | 126.1165098 | 0.058199883 |
| homeostatic | 9dpa | 54.89118773 | 53.75316003 | 54.32217388 | -0.04210771 |
| homeostatic | 9dpa | 62.92537644 | 55.00466291 | 58.96501967 | -0.19640801 |
| homeostatic | 9dpa | 174.2400672 | 169.8876024 | 172.0638348 | -0.034885641 |
| homeostatic | 9dpa | 26.53459839 | 20.06624496 | 23.30042167 | -0.401208224 |
| homeostatic | 9dpa | 517.4028648 | 508.2630407 | 512.8329528 | -0.026771043 |
| homeostatic | 9dpa | 26.2932431 | 24.98852943 | 25.64088626 | -0.074522774 |
| homeostatic | 9dpa | 140.5592619 | 158.4384311 | 149.4988465 | 0.172876042 |
| homeostatic | 9dpa | 24.25790478 | 22.77986937 | 23.51888707 | -0.100101932 |
| homeostatic | 9dpa | 86.24632798 | 83.8924587 | 85.06939334 | -0.041554237 |
| homeostatic | 9dpa | 51.39025988 | 45.792323 | 48.59129144 | -0.165712234 |
| homeostatic | 9dpa | 79.05630461 | 85.54708488 | 82.30169474 | 0.114629217 |
| homeostatic | 9dpa | 125.882302 | 143.696877 | 134.7895895 | 0.190516383 |
| homeostatic | 9dpa | 40.59485935 | 39.02032695 | 39.80759315 | -0.065142907 |
| homeostatic | 9dpa | 90.31838405 | 93.66572589 | 91.99205497 | 0.052486484 |
| homeostatic | 9dpa | 35.70934512 | 37.89057334 | 36.79995923 | 0.093633721 |
| homeostatic | 9dpa | 77.34011697 | 82.17897426 | 79.75954561 | 0.09017652 |
| homeostatic | 9dpa | 179.2461813 | 176.8796173 | 178.0628993 | -0.023121075 |
| homeostatic | 9dpa | 30.70378197 | 23.24965568 | 26.97671882 | -0.40089679 |
| homeostatic | 9dpa | 141.9303975 | 149.3301702 | 145.6302838 | 0.069815655 |
| homeostatic | 9dpa | 314.6660391 | 304.4422387 | 309.5541389 | -0.048466274 |
| homeostatic | 9dpa | 279.6417233 | 285.8153546 | 282.7285389 | 0.024717572 |
| homeostatic | 9dpa | 37.9543667 | 28.6645883 | 33.3094775 | -0.405637042 |
| homeostatic | 9dpa | 48.64813273 | 52.0450516 | 50.34659217 | 0.097509582 |
| homeostatic | 9dpa | 217.1014595 | 229.9137644 | 223.5076119 | 0.081187229 |
| homeostatic | 9dpa | 92.21969472 | 80.96686204 | 86.59327838 | -0.188457973 |
| homeostatic | 9dpa | 31.15993497 | 22.30782552 | 26.73388025 | -0.481289665 |
| homeostatic | 9dpa | 98.75235111 | 102.7158826 | 100.7341169 | 0.056973444 |
| homeostatic | 9dpa | 21.41071742 | 25.13794317 | 23.27433029 | 0.233196732 |
| homeostatic | 9dpa | 88.17675249 | 77.83525421 | 83.00600335 | -0.180348577 |
| homeostatic | 9dpa | 48.44528969 | 45.67786885 | 47.06157927 | -0.087759502 |
| homeostatic | 9dpa | 1114.458533 | 1126.155703 | 1120.307118 | 0.015860572 |
| homeostatic | 9dpa | 58.42463267 | 51.48565985 | 54.95514626 | -0.181803023 |
| homeostatic | 9dpa | 376.0781242 | 371.5839905 | 373.8310573 | -0.018796167 |
| homeostatic | 9dpa | 77.56648351 | 75.17207102 | 76.36927727 | -0.04101814 |
| homeostatic | 9dpa | 30.22944164 | 42.16374909 | 36.19659536 | 0.480220549 |
| homeostatic | 9dpa | 650.7939499 | 658.7458434 | 654.7698967 | 0.017080577 |
| homeostatic | 9dpa | 56.2446789 | 47.58759791 | 51.9161384 | -0.241320958 |
| homeostatic | 9dpa | 81.18259419 | 75.23113767 | 78.20686593 | -0.108345649 |
| homeostatic | 9dpa | 32.18869187 | 30.1125822 | 31.15063704 | -0.096105643 |

| | | | | | |
|---|---|---|---|---|---|
| homeostatic | 9dpa | 33.93088341 | 27.32752435 | 30.62920388 | -0.309991457 |
| homeostatic | 9dpa | 49.93346529 | 66.08109918 | 58.00728224 | 0.40375273 |
| homeostatic | 9dpa | 284.8605027 | 327.3417714 | 306.1011371 | 0.200492016 |
| homeostatic | 9dpa | 25.1908697 | 18.03239189 | 21.61163079 | -0.479943733 |
| homeostatic | 9dpa | 254.4554072 | 248.6512329 | 251.5533201 | -0.035171347 |
| homeostatic | 9dpa | 245.9762257 | 250.3684526 | 248.1723392 | 0.020666289 |
| homeostatic | 9dpa | 331.9410205 | 345.8513881 | 338.8962043 | 0.059083715 |
| homeostatic | 9dpa | 39.92617314 | 44.30645184 | 42.11631249 | 0.152587052 |
| homeostatic | 9dpa | 39.09439164 | 38.02912053 | 38.56175608 | -0.042923502 |
| homeostatic | 9dpa | 38.8191006 | 34.66548799 | 36.74229429 | -0.162232184 |
| homeostatic | 9dpa | 109.1659947 | 122.1922857 | 115.6791402 | 0.161914193 |
| homeostatic | 9dpa | 63.1460125 | 88.01228392 | 75.57914821 | 0.478328108 |
| homeostatic | 9dpa | 26.76971716 | 28.66932085 | 27.719519 | 0.094334256 |
| homeostatic | 9dpa | 98.69743623 | 91.92203523 | 95.30973573 | -0.105324941 |
| homeostatic | 9dpa | 43.48997939 | 39.74020443 | 41.61509191 | -0.118965822 |
| homeostatic | 9dpa | 60.09406904 | 53.4314662 | 56.76276762 | -0.170111275 |
| homeostatic | 9dpa | 26.13450554 | 19.79451729 | 22.96451142 | -0.399898869 |
| homeostatic | 9dpa | 326.4245933 | 324.5617906 | 325.493192 | -0.010822829 |
| homeostatic | 9dpa | 51.53828294 | 53.55754598 | 52.54791446 | 0.062411423 |
| homeostatic | 9dpa | 51.49782519 | 41.50161125 | 46.49971822 | -0.311254014 |
| homeostatic | 9dpa | 164.4223874 | 170.3510914 | 167.3867394 | 0.053785439 |
| homeostatic | 9dpa | 83.90965787 | 99.6682016 | 91.78892973 | 0.248678401 |
| homeostatic | 9dpa | 1355.07475 | 1373.161985 | 1364.118367 | 0.019955598 |
| homeostatic | 9dpa | 29.46455086 | 25.21119969 | 27.33787527 | -0.224240523 |
| homeostatic | 9dpa | 29.46455086 | 25.21119969 | 27.33787527 | -0.224240523 |
| homeostatic | 9dpa | 78.49099694 | 80.72908914 | 79.61004304 | 0.048402212 |
| homeostatic | 9dpa | 70.35574256 | 97.99404661 | 84.17489458 | 0.477466775 |
| homeostatic | 9dpa | 22.59097662 | 18.18844923 | 20.38971292 | -0.314757498 |
| homeostatic | 9dpa | 52.54462839 | 55.32182218 | 53.93322529 | 0.071107034 |
| homeostatic | 9dpa | 56.39152593 | 47.36301859 | 51.87727226 | -0.253653542 |
| homeostatic | 9dpa | 202.6812312 | 205.5513178 | 204.1162745 | 0.019699226 |
| homeostatic | 9dpa | 156.2568448 | 164.2391415 | 160.2479932 | 0.072071436 |
| homeostatic | 9dpa | 1714.885053 | 1732.079388 | 1723.482221 | 0.015021756 |
| homeostatic | 9dpa | 55.76727278 | 58.63453463 | 57.2009037 | 0.063116707 |
| homeostatic | 9dpa | 12.47658124 | 15.73788158 | 14.10723141 | 0.331061244 |
| homeostatic | 9dpa | 113.8479168 | 116.6820695 | 115.2649931 | 0.035466218 |
| homeostatic | 9dpa | 24.95700021 | 21.18477905 | 23.07088963 | -0.23875625 |
| homeostatic | 9dpa | 200.6287134 | 211.9079013 | 206.2683074 | 0.075855298 |
| homeostatic | 9dpa | 28.3843858 | 29.46948913 | 28.92693747 | 0.046003525 |
| homeostatic | 9dpa | 74.27414749 | 72.25461489 | 73.26438119 | -0.045958447 |
| homeostatic | 9dpa | 399.0663491 | 414.7679354 | 406.9171422 | 0.055912659 |
| homeostatic | 9dpa | 40.73289804 | 45.17375917 | 42.95332861 | 0.151226204 |
| homeostatic | 9dpa | 35.09667383 | 41.22222205 | 38.15944794 | 0.232280528 |
| homeostatic | 9dpa | 849.0506944 | 809.5337859 | 829.2922401 | -0.068907503 |
| homeostatic | 9dpa | 242.9443957 | 247.7052756 | 245.3248356 | 0.028758449 |

| | | | | | |
|---|---|---|---|---|---|
| homeostatic | 9dpa | 47.78388495 | 50.77650515 | 49.28019505 | 0.091199628 |
| homeostatic | 9dpa | 43.70251749 | 42.59661388 | 43.14956568 | -0.049031483 |
| homeostatic | 9dpa | 43.46892924 | 38.95157476 | 41.210252 | -0.157103268 |
| homeostatic | 9dpa | 30.04708015 | 22.65484966 | 26.35096491 | -0.405363041 |
| homeostatic | 9dpa | 114.0811881 | 112.3918495 | 113.2365188 | -0.029824038 |
| homeostatic | 9dpa | 126.7452741 | 122.0103112 | 124.3777926 | -0.056832564 |
| homeostatic | 9dpa | 424.0263084 | 415.0409251 | 419.5336167 | -0.032213116 |
| homeostatic | 9dpa | 34.47698725 | 29.38896239 | 31.93297482 | -0.22847954 |
| homeostatic | 9dpa | 167.924955 | 165.0864819 | 166.5057184 | -0.025856965 |
| homeostatic | 9dpa | 291.2509075 | 284.1882865 | 287.719597 | -0.034600165 |
| homeostatic | 9dpa | 34.5575418 | 38.80219496 | 36.67986838 | 0.16731614 |
| homeostatic | 9dpa | 44.9857705 | 43.58274643 | 44.28425847 | -0.050177955 |
| homeostatic | 9dpa | 28.26850488 | 26.96744761 | 27.61797624 | -0.061715877 |
| homeostatic | 9dpa | 113.1870513 | 120.2471715 | 116.7171114 | 0.085680858 |
| homeostatic | 9dpa | 52.28470065 | 46.67523351 | 49.47996708 | -0.162238931 |
| homeostatic | 9dpa | 52.28470065 | 46.67523351 | 49.47996708 | -0.162238931 |
| homeostatic | 9dpa | 49.84878073 | 47.57090836 | 48.70984454 | -0.079539639 |
| homeostatic | 9dpa | 365.8643854 | 373.762935 | 369.8136602 | 0.030351107 |
| homeostatic | 9dpa | 56.33597339 | 54.76607624 | 55.55102482 | -0.030846963 |
| homeostatic | 9dpa | 31.2048828 | 34.63921133 | 32.92204707 | 0.153084528 |
| homeostatic | 9dpa | 47.72054323 | 53.70656448 | 50.71355386 | 0.1744082 |
| homeostatic | 9dpa | 305.1547613 | 302.097695 | 303.6262282 | -0.020579176 |
| homeostatic | 9dpa | 1442.636165 | 1480.107813 | 1461.371989 | 0.037086291 |
| homeostatic | 9dpa | 107.5567551 | 115.9365654 | 111.7466603 | 0.109471658 |
| homeostatic | 9dpa | 61.30910763 | 54.79050406 | 58.04980584 | -0.162053296 |
| homeostatic | 9dpa | 25.55042078 | 20.69061266 | 23.12051672 | -0.303074383 |
| homeostatic | 9dpa | 755.483545 | 779.1514396 | 767.3174923 | 0.043435347 |
| homeostatic | 9dpa | 57.21171091 | 61.19807297 | 59.20489194 | 0.097682664 |
| homeostatic | 9dpa | 320.9336536 | 314.681027 | 317.8073403 | -0.031440881 |
| homeostatic | 9dpa | 20.05627199 | 22.92851215 | 21.49239207 | 0.194403127 |
| homeostatic | 9dpa | 37.60884233 | 46.28820293 | 41.94852263 | 0.30001693 |
| homeostatic | 9dpa | 54.35059648 | 41.42566709 | 47.88813178 | -0.39124056 |
| homeostatic | 9dpa | 130.5536045 | 170.8670361 | 150.7103203 | 0.38791703 |
| homeostatic | 9dpa | 60.5602818 | 68.30628305 | 64.43328242 | 0.174826205 |
| homeostatic | 9dpa | 68.9747198 | 70.79824273 | 69.88648127 | 0.037260456 |
| homeostatic | 9dpa | 188.9827338 | 180.7222995 | 184.8525167 | -0.068369542 |
| homeostatic | 9dpa | 145.4769354 | 156.1948192 | 150.8358773 | 0.103241538 |
| homeostatic | 9dpa | 100.4104111 | 103.7775418 | 102.0939764 | 0.048931722 |
| homeostatic | 9dpa | 12.48004471 | 17.28818132 | 14.88411302 | 0.472643357 |
| homeostatic | 9dpa | 48.66088899 | 50.67407299 | 49.66748099 | 0.058768947 |
| homeostatic | 9dpa | 23.31114757 | 20.98604024 | 22.14859391 | -0.14399845 |
| homeostatic | 9dpa | 79.29090596 | 57.19870799 | 68.24480697 | -0.470730549 |
| homeostatic | 9dpa | 1417.545147 | 1384.659746 | 1401.102446 | -0.034569256 |
| homeostatic | 9dpa | 59.41861609 | 58.08330137 | 58.75095873 | -0.040938145 |
| homeostatic | 9dpa | 10315.64732 | 10392.61735 | 10354.13233 | 0.010670112 |

| | | | | | |
|---|---|---|---|---|---|
| homeostatic | 9dpa | 44.84545697 | 43.81112088 | 44.32828892 | -0.040670679 |
| homeostatic | 9dpa | 131.2728999 | 100.3975424 | 115.8352212 | -0.386971917 |
| homeostatic | 9dpa | 165.4654145 | 170.8936451 | 168.1795298 | 0.047044124 |
| homeostatic | 9dpa | 52.82914286 | 53.70702084 | 53.26808185 | 0.029646279 |
| homeostatic | 9dpa | 81.80180877 | 69.23393503 | 75.5178719 | -0.240448411 |
| homeostatic | 9dpa | 81.80180877 | 69.23393503 | 75.5178719 | -0.240448411 |
| homeostatic | 9dpa | 114.9691167 | 112.1651639 | 113.5671403 | -0.033018909 |
| homeostatic | 9dpa | 363.9661134 | 351.6593735 | 357.8127434 | -0.048457966 |
| homeostatic | 9dpa | 53.39498386 | 50.5732035 | 51.98409368 | -0.085174274 |
| homeostatic | 9dpa | 25.30540768 | 26.21316092 | 25.7592843 | 0.043935707 |
| homeostatic | 9dpa | 105.3539232 | 101.0865869 | 103.220255 | -0.062305057 |
| homeostatic | 9dpa | 78.46146668 | 81.19689256 | 79.82917962 | 0.049001329 |
| homeostatic | 9dpa | 25.49119825 | 27.16902256 | 26.33011041 | 0.102609569 |
| homeostatic | 9dpa | 113.8377669 | 96.97722227 | 105.4074946 | -0.231704275 |
| homeostatic | 9dpa | 47.28880325 | 39.73807115 | 43.5134372 | -0.247921378 |
| homeostatic | 9dpa | 22.81352382 | 31.54791889 | 27.18072135 | 0.468692955 |
| homeostatic | 9dpa | 104.7263122 | 110.5867116 | 107.6565119 | 0.078486418 |
| homeostatic | 9dpa | 28.43555122 | 26.06986283 | 27.25270703 | -0.121393669 |
| homeostatic | 9dpa | 45.55965837 | 59.88108684 | 52.72037261 | 0.393553371 |
| homeostatic | 9dpa | 1613.008518 | 1582.893711 | 1597.951114 | -0.026093349 |
| homeostatic | 9dpa | 51.60580902 | 50.41874108 | 51.01227505 | -0.04129761 |
| homeostatic | 9dpa | 88.90888055 | 99.1018214 | 94.00535097 | 0.157149848 |
| homeostatic | 9dpa | 35.61601965 | 36.89938534 | 36.2577025 | 0.050087914 |
| homeostatic | 9dpa | 110.6609568 | 113.9932857 | 112.3271213 | 0.050933618 |
| homeostatic | 9dpa | 413.1099682 | 400.1047003 | 406.6073343 | -0.045989314 |
| homeostatic | 9dpa | 40.243986 | 38.67397361 | 39.45897981 | -0.063755833 |
| homeostatic | 9dpa | 65.83328528 | 53.2630954 | 59.54819034 | -0.306707347 |
| homeostatic | 9dpa | 108.0052209 | 113.8036024 | 110.9044116 | 0.078327469 |
| homeostatic | 9dpa | 44.67050734 | 43.1193656 | 43.89493647 | -0.056991741 |
| homeostatic | 9dpa | 64.55913025 | 67.2690767 | 65.91410347 | 0.063046472 |
| homeostatic | 9dpa | 24.47433088 | 19.86662901 | 22.17047994 | -0.299619144 |
| homeostatic | 9dpa | 33.28011923 | 25.19806078 | 29.23909 | -0.400992829 |
| homeostatic | 9dpa | 43.14459065 | 38.63971592 | 40.89215329 | -0.162926936 |
| homeostatic | 9dpa | 59.8516283 | 62.74270729 | 61.2971678 | 0.067244034 |
| homeostatic | 9dpa | 65.62967335 | 73.86848476 | 69.74907906 | 0.168957086 |
| homeostatic | 9dpa | 21403.9882 | 21727.21166 | 21565.59993 | 0.021676252 |
| homeostatic | 9dpa | 28.64196653 | 26.80524381 | 27.72360517 | -0.105205043 |
| homeostatic | 9dpa | 22.29361794 | 23.46310466 | 22.8783613 | 0.083885578 |
| homeostatic | 9dpa | 227.8761725 | 240.223482 | 234.0498273 | 0.074394898 |
| homeostatic | 9dpa | 227.8761725 | 240.223482 | 234.0498273 | 0.074394898 |
| homeostatic | 9dpa | 97.34115668 | 94.82397427 | 96.08256547 | -0.0320859 |
| homeostatic | 9dpa | 141.5281403 | 161.5391515 | 151.5336459 | 0.190087777 |
| homeostatic | 9dpa | 23.00091584 | 31.7644569 | 27.38268637 | 0.465693597 |
| homeostatic | 9dpa | 70.55979209 | 51.09177701 | 60.82578455 | -0.464914594 |
| homeostatic | 9dpa | 115.9052318 | 108.7967606 | 112.3509962 | -0.090694052 |

| | | | | | |
|---|---|---|---|---|---|
| homeostatic | 9dpa | 6309.013772 | 6223.185322 | 6266.099547 | -0.019661482 |
| homeostatic | 9dpa | 54.20541473 | 46.06410064 | 50.13475768 | -0.234132821 |
| homeostatic | 9dpa | 82.697767 | 76.48262803 | 79.59019751 | -0.112729766 |
| homeostatic | 9dpa | 67.21310841 | 76.13590703 | 71.67450772 | 0.179490865 |
| homeostatic | 9dpa | 25.58701238 | 27.74457914 | 26.66579576 | 0.1114106 |
| homeostatic | 9dpa | 1737.208732 | 1717.071883 | 1727.140307 | -0.01570968 |
| homeostatic | 9dpa | 91.82564889 | 90.79878388 | 91.31221638 | -0.027816213 |
| homeostatic | 9dpa | 19.22751222 | 25.25149241 | 22.23950232 | 0.392295454 |
| homeostatic | 9dpa | 19.65760449 | 16.88725707 | 18.27243078 | -0.224737834 |
| homeostatic | 9dpa | 24.20750035 | 19.67162946 | 21.9395649 | -0.301918532 |
| homeostatic | 9dpa | 76.44740869 | 85.77149167 | 81.10945018 | 0.165932888 |
| homeostatic | 9dpa | 19.76402037 | 23.25826381 | 21.51114209 | 0.231513179 |
| homeostatic | 9dpa | 141.8247452 | 139.5218076 | 140.6732764 | -0.019400247 |
| homeostatic | 9dpa | 127.2648832 | 134.2340459 | 130.7494645 | 0.076615219 |
| homeostatic | 9dpa | 27.33412066 | 23.36635856 | 25.35023961 | -0.223234483 |
| homeostatic | 9dpa | 36.80901892 | 41.29901582 | 39.05401737 | 0.164887462 |
| homeostatic | 9dpa | 68.16156414 | 64.59926487 | 66.38041451 | -0.08368365 |
| homeostatic | 9dpa | 57.30258139 | 61.30468542 | 59.30363341 | 0.094287554 |
| homeostatic | 9dpa | 206.9296477 | 196.5813684 | 201.755508 | -0.073167346 |
| homeostatic | 9dpa | 122.9283333 | 125.8766841 | 124.4025087 | 0.037185968 |
| homeostatic | 9dpa | 32.02583866 | 37.64634228 | 34.83609047 | 0.231148273 |
| homeostatic | 9dpa | 94.42919364 | 91.81929509 | 93.12424437 | -0.048779719 |
| homeostatic | 9dpa | 22.35401969 | 23.80784061 | 23.08093015 | 0.089830171 |
| homeostatic | 9dpa | 334.7268339 | 319.2985599 | 327.0126969 | -0.069149063 |
| homeostatic | 9dpa | 26.47128346 | 20.29895174 | 23.3851176 | -0.38188696 |
| homeostatic | 9dpa | 1600.442914 | 1614.611353 | 1607.527134 | 0.012040035 |
| homeostatic | 9dpa | 41.84189595 | 51.86721606 | 46.85455601 | 0.309036383 |
| homeostatic | 9dpa | 502.3715765 | 497.4099533 | 499.8907649 | -0.014340514 |
| homeostatic | 9dpa | 63.70677618 | 75.31901903 | 69.51289761 | 0.241561762 |
| homeostatic | 9dpa | 39.13550423 | 37.25015292 | 38.19282858 | -0.072897611 |
| homeostatic | 9dpa | 84.90165962 | 79.2688536 | 82.08525661 | -0.097901174 |
| homeostatic | 9dpa | 105.9136098 | 124.4086159 | 115.1611129 | 0.231424902 |
| homeostatic | 9dpa | 27.85650231 | 22.46998648 | 25.1632444 | -0.31227292 |
| homeostatic | 9dpa | 246.8559213 | 250.4929877 | 248.6744545 | 0.024343052 |
| homeostatic | 9dpa | 23.70270715 | 26.31651849 | 25.00961282 | 0.145849317 |
| homeostatic | 9dpa | 41.38573531 | 40.20386523 | 40.79480027 | -0.04358053 |
| homeostatic | 9dpa | 115.9998803 | 118.5781086 | 117.2889945 | 0.032445264 |
| homeostatic | 9dpa | 319.6524284 | 325.1955534 | 322.4239909 | 0.02611801 |
| homeostatic | 9dpa | 42.23014308 | 47.72878289 | 44.97946299 | 0.175626497 |
| homeostatic | 9dpa | 30.11057858 | 22.93930704 | 26.52494281 | -0.394065428 |
| homeostatic | 9dpa | 48.7244898 | 41.82483616 | 45.27466298 | -0.220417293 |
| homeostatic | 9dpa | 46.84274724 | 50.67580906 | 48.75927815 | 0.108477483 |
| homeostatic | 9dpa | 86.10567499 | 82.76806838 | 84.43687168 | -0.058578765 |
| homeostatic | 9dpa | 48.75806025 | 52.80282095 | 50.7804406 | 0.118863486 |
| homeostatic | 9dpa | 64.48443386 | 52.21573491 | 58.35008439 | -0.304082021 |

| | | | | | |
|---|---|---|---|---|---|
| homeostatic | 9dpa | 45.12888678 | 42.39447891 | 43.76168284 | -0.090296071 |
| homeostatic | 9dpa | 18.63576398 | 15.91223495 | 17.27399946 | -0.225871582 |
| homeostatic | 9dpa | 1560.816426 | 1537.419746 | 1549.118086 | -0.021387508 |
| homeostatic | 9dpa | 7234.138219 | 7068.314933 | 7151.226576 | -0.033273675 |
| homeostatic | 9dpa | 65.83979546 | 62.25815309 | 64.04897428 | -0.079387079 |
| homeostatic | 9dpa | 29.79963301 | 22.77672144 | 26.28817723 | -0.387558903 |
| homeostatic | 9dpa | 45.00776372 | 32.7413632 | 38.87456346 | -0.459595195 |
| homeostatic | 9dpa | 250.3637541 | 245.3846558 | 247.874205 | -0.029282847 |
| homeostatic | 9dpa | 64.4679717 | 63.60367405 | 64.03582287 | -0.030316007 |
| homeostatic | 9dpa | 37.29241543 | 45.74075675 | 41.51658609 | 0.294833341 |
| homeostatic | 9dpa | 622.6561112 | 611.4077704 | 617.0319408 | -0.024605219 |
| homeostatic | 9dpa | 30.59234069 | 34.16836111 | 32.3803509 | 0.164211395 |
| homeostatic | 9dpa | 26.11102496 | 32.16823644 | 29.1396307 | 0.29944239 |
| homeostatic | 9dpa | 17.21206391 | 13.13566168 | 15.1738628 | -0.391160388 |
| homeostatic | 9dpa | 464.8540472 | 473.2827756 | 469.0684114 | 0.025711836 |
| homeostatic | 9dpa | 94.42633991 | 97.62057176 | 96.02345583 | 0.046448643 |
| homeostatic | 9dpa | 107.5212753 | 87.25099689 | 97.38613609 | -0.300690701 |
| homeostatic | 9dpa | 31.53996826 | 41.24488601 | 36.39242713 | 0.386223993 |
| homeostatic | 9dpa | 47.90055006 | 53.22792876 | 50.56423941 | 0.150659571 |
| homeostatic | 9dpa | 305.2444507 | 315.4297744 | 310.3371125 | 0.04817065 |
| homeostatic | 9dpa | 58.3084449 | 68.19417809 | 63.2513115 | 0.225592831 |
| homeostatic | 9dpa | 39.52534074 | 35.47400428 | 37.49967251 | -0.155748604 |
| homeostatic | 9dpa | 49.92028965 | 61.5272506 | 55.72377013 | 0.301109341 |
| homeostatic | 9dpa | 39.50160671 | 40.79191015 | 40.14675843 | 0.04528863 |
| homeostatic | 9dpa | 100.6162186 | 115.2562595 | 107.936239 | 0.19468584 |
| homeostatic | 9dpa | 15.34594916 | 11.16759675 | 13.25677296 | -0.459058604 |
| homeostatic | 9dpa | 82.04833021 | 80.08979652 | 81.06906336 | -0.031347829 |
| homeostatic | 9dpa | 57.93644441 | 62.02118187 | 59.97881314 | 0.090991718 |
| homeostatic | 9dpa | 22.64038505 | 26.88044068 | 24.76041287 | 0.245537609 |
| homeostatic | 9dpa | 91.7383576 | 78.45771932 | 85.09803846 | -0.226207753 |
| homeostatic | 9dpa | 91.7383576 | 78.45771932 | 85.09803846 | -0.226207753 |
| homeostatic | 9dpa | 91.7383576 | 78.45771932 | 85.09803846 | -0.226207753 |
| homeostatic | 9dpa | 62.59808365 | 47.95383923 | 55.27596144 | -0.383703823 |
| homeostatic | 9dpa | 63.26077174 | 60.65477619 | 61.95777396 | -0.058105099 |
| homeostatic | 9dpa | 58.71413317 | 62.72744957 | 60.72079137 | 0.090913766 |
| homeostatic | 9dpa | 32.02865205 | 30.52210552 | 31.27537879 | -0.072230543 |
| homeostatic | 9dpa | 81.47151773 | 91.25314007 | 86.3623289 | 0.162256614 |
| homeostatic | 9dpa | 99.71190131 | 98.12137875 | 98.91664003 | -0.022839842 |
| homeostatic | 9dpa | 24.77340386 | 20.1174836 | 22.44544373 | -0.299017619 |
| homeostatic | 9dpa | 28.98671508 | 25.75859809 | 27.37265659 | -0.170667453 |
| homeostatic | 9dpa | 26.23800222 | 20.09993217 | 23.1689672 | -0.384398715 |
| homeostatic | 9dpa | 61.61382542 | 57.67265347 | 59.64323945 | -0.091061545 |
| homeostatic | 9dpa | 32.73052703 | 36.85666851 | 34.79359777 | 0.16851169 |
| homeostatic | 9dpa | 54.62792853 | 44.46212096 | 49.54502475 | -0.296289178 |
| homeostatic | 9dpa | 274.5072584 | 285.0271936 | 279.767226 | 0.054466258 |

| | | | | | |
|---|---|---|---|---|---|
| homeostatic | 9dpa | 118.3691137 | 110.390581 | 114.3798473 | -0.099251653 |
| homeostatic | 9dpa | 354.5016484 | 348.8838056 | 351.692727 | -0.024583317 |
| homeostatic | 9dpa | 118.5441135 | 111.6501542 | 115.0971338 | -0.087725685 |
| homeostatic | 9dpa | 802.5541065 | 810.6291726 | 806.5916395 | 0.014337104 |
| homeostatic | 9dpa | 35.58087932 | 27.23266201 | 31.40677067 | -0.386777922 |
| homeostatic | 9dpa | 717.0339495 | 689.8754484 | 703.454699 | -0.055358115 |
| homeostatic | 9dpa | 77.20073957 | 83.09918454 | 80.14996206 | 0.102215311 |
| homeostatic | 9dpa | 66.21486182 | 90.74071965 | 78.47779074 | 0.454839213 |
| homeostatic | 9dpa | 37.25426238 | 27.19824052 | 32.22625145 | -0.455242581 |
| homeostatic | 9dpa | 18.83503411 | 14.3871392 | 16.61108665 | -0.389415458 |
| homeostatic | 9dpa | 202.475236 | 209.8243496 | 206.1497928 | 0.053982853 |
| homeostatic | 9dpa | 33.10197778 | 35.16999575 | 34.13598676 | 0.07472679 |
| homeostatic | 9dpa | 61.67839952 | 68.7497654 | 65.21408246 | 0.155348673 |
| homeostatic | 9dpa | 179.0175811 | 183.1587824 | 181.0881818 | 0.037242293 |
| homeostatic | 9dpa | 29.19042331 | 24.87582592 | 27.03312462 | -0.232159795 |
| homeostatic | 9dpa | 140.556494 | 156.242706 | 148.3996 | 0.152845002 |
| homeostatic | 9dpa | 52.57133283 | 57.38275469 | 54.97704376 | 0.124249789 |
| homeostatic | 9dpa | 49.72949979 | 58.53183429 | 54.13066704 | 0.234863254 |
| homeostatic | 9dpa | 116.6827942 | 113.1751571 | 114.9289756 | -0.051951963 |
| homeostatic | 9dpa | 216.7364332 | 225.2721171 | 221.0042751 | 0.052986984 |
| homeostatic | 9dpa | 109.032488 | 106.8640167 | 107.9482524 | -0.035029825 |
| homeostatic | 9dpa | 26.92865999 | 25.03795829 | 25.98330914 | -0.090441408 |
| homeostatic | 9dpa | 571.6485793 | 582.1638473 | 576.9062133 | 0.027385134 |
| homeostatic | 9dpa | 166.9028864 | 170.8282298 | 168.8655581 | 0.034234645 |
| homeostatic | 9dpa | 1355.295393 | 1370.899573 | 1363.097483 | 0.014869767 |
| homeostatic | 9dpa | 137.7969861 | 132.7701119 | 135.283549 | -0.056154333 |
| homeostatic | 9dpa | 33.21131873 | 30.67100661 | 31.94116267 | -0.116008795 |
| homeostatic | 9dpa | 690.448495 | 707.304558 | 698.8765265 | 0.033432208 |
| homeostatic | 9dpa | 29.73935538 | 36.36680785 | 33.05308161 | 0.291907392 |
| homeostatic | 9dpa | 327.725913 | 324.3956639 | 326.0607885 | -0.016123917 |
| homeostatic | 9dpa | 50.28418905 | 43.22781315 | 46.7560011 | -0.21717629 |
| homeostatic | 9dpa | 21.35474318 | 27.77588989 | 24.56531653 | 0.379434355 |
| homeostatic | 9dpa | 757.4499792 | 747.1874857 | 752.3187324 | -0.015812896 |
| homeostatic | 9dpa | 61.25108051 | 68.4498879 | 64.85048421 | 0.160892292 |
| homeostatic | 9dpa | 2893.398694 | 2914.082958 | 2903.740826 | 0.009773145 |
| homeostatic | 9dpa | 161.107792 | 165.1148252 | 163.1113086 | 0.029861685 |
| homeostatic | 9dpa | 36.52092089 | 42.53884454 | 39.52988272 | 0.220627318 |
| homeostatic | 9dpa | 68.20451643 | 66.38789351 | 67.29620497 | -0.043837677 |
| homeostatic | 9dpa | 37.91996021 | 32.39080644 | 35.15538332 | -0.228387031 |
| homeostatic | 9dpa | 209.5163172 | 172.7967787 | 191.156548 | -0.277819982 |
| homeostatic | 9dpa | 273.2031741 | 262.5948991 | 267.8990366 | -0.0584627 |
| homeostatic | 9dpa | 127.8452482 | 123.4747128 | 125.6599805 | -0.05449661 |
| homeostatic | 9dpa | 64.64153917 | 75.73551893 | 70.18852905 | 0.229189808 |
| homeostatic | 9dpa | 33.77806201 | 24.69189067 | 29.23497634 | -0.451264553 |
| homeostatic | 9dpa | 46.43385742 | 54.44415396 | 50.43900569 | 0.228577645 |

| | | | | | |
|---|---|---|---|---|---|
| homeostatic | 9dpa | 57.31518069 | 55.60780174 | 56.46149121 | -0.034249226 |
| homeostatic | 9dpa | 67.50376228 | 74.32571318 | 70.91473773 | 0.136102452 |
| homeostatic | 9dpa | 35.44008804 | 32.91504074 | 34.17756439 | -0.116110563 |
| homeostatic | 9dpa | 117.6276462 | 123.5495311 | 120.5885887 | 0.069760742 |
| homeostatic | 9dpa | 55.83892441 | 68.66843643 | 62.25368042 | 0.297792006 |
| homeostatic | 9dpa | 18.11147588 | 15.53953746 | 16.82550667 | -0.219588113 |
| homeostatic | 9dpa | 54.04075832 | 51.67533105 | 52.85804469 | -0.052850528 |
| homeostatic | 9dpa | 1874.082924 | 1894.15304 | 1884.117982 | 0.014587585 |
| homeostatic | 9dpa | 52.82688927 | 43.17450854 | 48.00069891 | -0.291504428 |
| homeostatic | 9dpa | 24.02531235 | 25.94958827 | 24.98745031 | 0.101974218 |
| homeostatic | 9dpa | 1071.430945 | 1113.673634 | 1092.552289 | 0.055231766 |
| homeostatic | 9dpa | 74.27566511 | 79.62728043 | 76.95147277 | 0.098519482 |
| homeostatic | 9dpa | 24.17909038 | 17.72469607 | 20.95189322 | -0.449701494 |
| homeostatic | 9dpa | 24.17909038 | 17.72469607 | 20.95189322 | -0.449701494 |
| homeostatic | 9dpa | 58.87510818 | 57.79019262 | 58.3326504 | -0.032050803 |
| homeostatic | 9dpa | 29.9601215 | 38.77182033 | 34.36597092 | 0.372530441 |
| homeostatic | 9dpa | 2734.135961 | 2831.72175 | 2782.928855 | 0.050220354 |
| homeostatic | 9dpa | 31.54901508 | 29.65705749 | 30.60303629 | -0.094045594 |
| homeostatic | 9dpa | 76.30593674 | 68.00589638 | 72.15591656 | -0.164281161 |
| homeostatic | 9dpa | 119.8248261 | 124.3320311 | 122.0784286 | 0.057857743 |
| homeostatic | 9dpa | 483.5969973 | 465.1681726 | 474.382585 | -0.0563875 |
| homeostatic | 9dpa | 39.58875881 | 37.41924532 | 38.50400206 | -0.081870114 |
| homeostatic | 9dpa | 39.58875881 | 37.41924532 | 38.50400206 | -0.081870114 |
| homeostatic | 9dpa | 39.58875881 | 37.41924532 | 38.50400206 | -0.081870114 |
| homeostatic | 9dpa | 39.58875881 | 37.41924532 | 38.50400206 | -0.081870114 |
| homeostatic | 9dpa | 444.3672965 | 432.6329345 | 438.5001155 | -0.038922457 |
| homeostatic | 9dpa | 232.0207759 | 223.467168 | 227.7439719 | -0.055115693 |
| homeostatic | 9dpa | 115.907915 | 94.41288698 | 105.160401 | -0.295685538 |
| homeostatic | 9dpa | 86.74912186 | 89.01880731 | 87.88396458 | 0.033127915 |
| homeostatic | 9dpa | 45.33589558 | 43.08976714 | 44.21283136 | -0.056020373 |
| homeostatic | 9dpa | 55.86448718 | 53.43056433 | 54.64752576 | -0.062559774 |
| homeostatic | 9dpa | 215.2408498 | 208.6891845 | 211.9650171 | -0.04802243 |
| homeostatic | 9dpa | 98.75290504 | 102.6158926 | 100.6843988 | 0.052467211 |
| homeostatic | 9dpa | 20.77171158 | 15.91557227 | 18.34364193 | -0.381537779 |
| homeostatic | 9dpa | 44.01976258 | 37.64087362 | 40.8303181 | -0.226154788 |
| homeostatic | 9dpa | 99.3409233 | 106.176801 | 102.7588621 | 0.09858538 |
| homeostatic | 9dpa | 159.0780872 | 167.2628809 | 163.1704841 | 0.073752473 |
| homeostatic | 9dpa | 188.2586412 | 192.363438 | 190.3110396 | 0.036261889 |
| homeostatic | 9dpa | 205.7633693 | 208.2957 | 207.0295346 | 0.020780015 |
| homeostatic | 9dpa | 162.1558233 | 152.0203781 | 157.0881007 | -0.095050476 |
| homeostatic | 9dpa | 14095.0855 | 14229.0538 | 14162.06965 | 0.0136386 |
| homeostatic | 9dpa | 20.9520793 | 18.02328447 | 19.48768189 | -0.221234673 |
| homeostatic | 9dpa | 86.37720691 | 87.61772255 | 86.99746473 | 0.020741728 |
| homeostatic | 9dpa | 27.94666172 | 29.20912778 | 28.57789475 | 0.065120409 |
| homeostatic | 9dpa | 42.59062565 | 40.11797609 | 41.35430087 | -0.094522574 |

| | | | | | |
|---|---|---|---|---|---|
| homeostatic | 9dpa | 114.2139611 | 107.6374902 | 110.9257257 | -0.085270046 |
| homeostatic | 9dpa | 25.49158828 | 23.70735132 | 24.5994698 | -0.114061677 |
| homeostatic | 9dpa | 43.88446122 | 48.93449765 | 46.40947944 | 0.155218207 |
| homeostatic | 9dpa | 40.22668015 | 52.05443769 | 46.14055892 | 0.371563586 |
| homeostatic | 9dpa | 83.73227734 | 82.26787601 | 83.00007668 | -0.028132788 |
| homeostatic | 9dpa | 78.51267454 | 77.36140933 | 77.93704194 | -0.030087404 |
| homeostatic | 9dpa | 93.10763578 | 89.84040944 | 91.47402261 | -0.053995088 |
| homeostatic | 9dpa | 22.84018044 | 27.8148327 | 25.32750657 | 0.283956365 |
| homeostatic | 9dpa | 976.8508424 | 996.3530756 | 986.601959 | 0.028465922 |
| homeostatic | 9dpa | 26.40392064 | 19.36812462 | 22.88602263 | -0.444518738 |
| homeostatic | 9dpa | 46.97763344 | 42.26975751 | 44.62369548 | -0.153241718 |
| homeostatic | 9dpa | 108.7255171 | 139.0444289 | 123.884973 | 0.355129173 |
| homeostatic | 9dpa | 590.5708502 | 596.8931324 | 593.7319913 | 0.018817131 |
| homeostatic | 9dpa | 48.61777749 | 37.64734715 | 43.13256232 | -0.368791626 |
| homeostatic | 9dpa | 943.0244882 | 957.869385 | 950.4469366 | 0.022155763 |
| homeostatic | 9dpa | 54.60957538 | 51.8928962 | 53.25123579 | -0.062870782 |
| homeostatic | 9dpa | 240.3208783 | 230.4726046 | 235.3967414 | -0.059715174 |
| homeostatic | 9dpa | 5358.405753 | 5278.334977 | 5318.370365 | -0.021780037 |
| homeostatic | 9dpa | 41.3922996 | 44.52548334 | 42.95889147 | 0.096001368 |
| homeostatic | 9dpa | 72.53111912 | 89.19400106 | 80.86256009 | 0.297814785 |
| homeostatic | 9dpa | 33.56824022 | 29.80610796 | 31.68717409 | -0.171509467 |
| homeostatic | 9dpa | 22.10836158 | 24.19152561 | 23.1499436 | 0.125491337 |
| homeostatic | 9dpa | 502.2185654 | 494.8537705 | 498.5361679 | -0.024256044 |
| homeostatic | 9dpa | 226.4366289 | 231.1332012 | 228.7849151 | 0.030773655 |
| homeostatic | 9dpa | 22.57303188 | 29.14921894 | 25.86112541 | 0.368762491 |
| homeostatic | 9dpa | 1372.390114 | 1347.250032 | 1359.820073 | -0.026252282 |
| homeostatic | 9dpa | 307.6796757 | 303.6358063 | 305.657741 | -0.024690839 |
| homeostatic | 9dpa | 33.15139805 | 26.86737743 | 30.00938774 | -0.303814177 |
| homeostatic | 9dpa | 44.11421016 | 40.92381485 | 42.51901251 | -0.10583387 |
| homeostatic | 9dpa | 19.78312838 | 23.24276291 | 21.51294564 | 0.229377418 |
| homeostatic | 9dpa | 70.47617144 | 67.79279825 | 69.13448485 | -0.048368807 |
| homeostatic | 9dpa | 42.62028395 | 45.84975762 | 44.23502079 | 0.103648866 |
| homeostatic | 9dpa | 1040.543393 | 1031.4208 | 1035.982096 | -0.010472123 |
| homeostatic | 9dpa | 2137.003348 | 2124.933974 | 2130.968661 | -0.008372966 |
| homeostatic | 9dpa | 45.167788 | 38.90466791 | 42.03622796 | -0.217473547 |
| homeostatic | 9dpa | 142.8485915 | 122.0401336 | 132.4443626 | -0.227231285 |
| homeostatic | 9dpa | 47.08069401 | 57.81331176 | 52.44700289 | 0.295666202 |
| homeostatic | 9dpa | 36.43587507 | 35.33277286 | 35.88432396 | -0.045846214 |
| homeostatic | 9dpa | 135.364882 | 130.8665832 | 133.1157326 | -0.053084341 |
| homeostatic | 9dpa | 93.57263154 | 95.17150778 | 94.37206966 | 0.032458059 |
| homeostatic | 9dpa | 163.4670023 | 146.9141966 | 155.1905995 | -0.153675565 |
| homeostatic | 9dpa | 21.94175513 | 23.40991889 | 22.67583701 | 0.080248756 |
| homeostatic | 9dpa | 28.15471992 | 20.78067815 | 24.46769904 | -0.439850067 |
| homeostatic | 9dpa | 6728.190557 | 6647.986468 | 6688.088512 | -0.016976067 |
| homeostatic | 9dpa | 43.17116198 | 41.59507515 | 42.38311857 | -0.047463428 |

| | | | | | |
|---|---|---|---|---|---|
| homeostatic | 9dpa | 30.56181743 | 27.30353061 | 28.93267402 | -0.1636596 |
| homeostatic | 9dpa | 21.11490714 | 27.25744591 | 24.18617652 | 0.368627124 |
| homeostatic | 9dpa | 390.8938072 | 394.0399295 | 392.4668684 | 0.013062639 |
| homeostatic | 9dpa | 17.35173709 | 13.39733376 | 15.37453543 | -0.373618008 |
| homeostatic | 9dpa | 218.4202587 | 234.0228632 | 226.221561 | 0.100603344 |
| homeostatic | 9dpa | 32.42210833 | 25.18456599 | 28.80333716 | -0.365568316 |
| homeostatic | 9dpa | 628.0776601 | 631.1755678 | 629.626614 | 0.009192611 |
| homeostatic | 9dpa | 18.88887293 | 24.2972435 | 21.59305821 | 0.364486658 |
| homeostatic | 9dpa | 86.80592155 | 97.41023014 | 92.10807584 | 0.165343679 |
| homeostatic | 9dpa | 100.7280947 | 105.8587442 | 103.2934194 | 0.068692603 |
| homeostatic | 9dpa | 186.5522275 | 192.9445223 | 189.7483749 | 0.044559057 |
| homeostatic | 9dpa | 63.25814691 | 54.32712611 | 58.79263651 | -0.218803496 |
| homeostatic | 9dpa | 36.39510016 | 46.6983844 | 41.54674228 | 0.360135296 |
| homeostatic | 9dpa | 27.40409578 | 23.80873135 | 25.60641357 | -0.20178257 |
| homeostatic | 9dpa | 11.09337308 | 15.01405167 | 13.05371237 | 0.439108466 |
| homeostatic | 9dpa | 34.78069261 | 31.24916668 | 33.01492964 | -0.152780159 |
| homeostatic | 9dpa | 33.08334082 | 25.77689771 | 29.43011926 | -0.359165999 |
| homeostatic | 9dpa | 1047.013905 | 1031.770927 | 1039.392416 | -0.021483461 |
| homeostatic | 9dpa | 23498.63845 | 23134.43179 | 23316.53512 | -0.02245543 |
| homeostatic | 9dpa | 31.71385141 | 33.57698722 | 32.64541931 | 0.077299324 |
| homeostatic | 9dpa | 65.96846131 | 85.28316305 | 75.62581218 | 0.370454735 |
| homeostatic | 9dpa | 105.1991898 | 109.0583368 | 107.1287633 | 0.047657686 |
| homeostatic | 9dpa | 39.70022859 | 32.45312326 | 36.07667593 | -0.293371887 |
| homeostatic | 9dpa | 43.05966417 | 40.80745152 | 41.93355785 | -0.073759348 |
| homeostatic | 9dpa | 4440.134465 | 4470.238742 | 4455.186603 | 0.010147742 |
| homeostatic | 9dpa | 165.7024646 | 162.6802296 | 164.1913471 | -0.02378438 |
| homeostatic | 9dpa | 53.83344308 | 51.71446045 | 52.77395176 | -0.044864197 |
| homeostatic | 9dpa | 44.94209266 | 52.61644334 | 48.779268 | 0.226204258 |
| homeostatic | 9dpa | 42.590913 | 43.44550532 | 43.01820916 | 0.03840438 |
| homeostatic | 9dpa | 18.17882905 | 13.44632115 | 15.8125751 | -0.437475924 |
| homeostatic | 9dpa | 66.87825926 | 73.82021888 | 70.34923907 | 0.144692802 |
| homeostatic | 9dpa | 260.3158332 | 246.3990216 | 253.3574274 | -0.079222062 |
| homeostatic | 9dpa | 223.2656627 | 219.0001475 | 221.1329051 | -0.025564103 |
| homeostatic | 9dpa | 21.2379376 | 25.7913776 | 23.5146576 | 0.280370435 |
| homeostatic | 9dpa | 102.4109032 | 98.33441864 | 100.3726609 | -0.06476601 |
| homeostatic | 9dpa | 64.59911237 | 75.23174975 | 69.91543106 | 0.219194275 |
| homeostatic | 9dpa | 46.83808725 | 51.92043806 | 49.37926265 | 0.147027813 |
| homeostatic | 9dpa | 408.6065058 | 416.0663031 | 412.3364045 | 0.026381986 |
| homeostatic | 9dpa | 932.6112426 | 945.4390468 | 939.0251447 | 0.019284119 |
| homeostatic | 9dpa | 160.1301521 | 137.0484186 | 148.5892853 | -0.224693743 |
| homeostatic | 9dpa | 36.47780857 | 28.47215288 | 32.47498073 | -0.356976693 |
| homeostatic | 9dpa | 126.7525538 | 129.5577145 | 128.1551341 | 0.025206617 |
| homeostatic | 9dpa | 126.5287821 | 121.9463405 | 124.2375613 | -0.054387226 |
| homeostatic | 9dpa | 18.4809869 | 20.92550731 | 19.70324711 | 0.176482065 |
| homeostatic | 9dpa | 60.16444089 | 69.53576752 | 64.85010421 | 0.209662174 |

| | | | | | |
|---|---|---|---|---|---|
| homeostatic | 9dpa | 35.24934182 | 41.00206332 | 38.12570257 | 0.221603232 |
| homeostatic | 9dpa | 43.98021576 | 38.06060586 | 41.02041081 | -0.208377174 |
| homeostatic | 9dpa | 17.10438628 | 21.95617655 | 19.53028141 | 0.36116084 |
| homeostatic | 9dpa | 40.06277354 | 29.63494218 | 34.84885786 | -0.434367606 |
| homeostatic | 9dpa | 40.06277354 | 29.63494218 | 34.84885786 | -0.434367606 |
| homeostatic | 9dpa | 12727.3212 | 12346.21907 | 12536.77014 | -0.043818929 |
| homeostatic | 9dpa | 37.13670976 | 38.58517824 | 37.860944 | 0.054553862 |
| homeostatic | 9dpa | 27443.05764 | 26834.81422 | 27138.93593 | -0.032326105 |
| homeostatic | 9dpa | 28.24862806 | 32.87037861 | 30.55950334 | 0.220912869 |
| homeostatic | 9dpa | 147.3047586 | 141.4624798 | 144.3836192 | -0.053854316 |
| homeostatic | 9dpa | 13.57579325 | 16.56885297 | 15.07232311 | 0.287349097 |
| homeostatic | 9dpa | 9.429367116 | 12.75620633 | 11.09278672 | 0.435367802 |
| homeostatic | 9dpa | 31.99457609 | 43.20601745 | 37.60029677 | 0.433908688 |
| homeostatic | 9dpa | 31.99457609 | 43.20601745 | 37.60029677 | 0.433908688 |
| homeostatic | 9dpa | 36.76958714 | 44.49934401 | 40.63446558 | 0.276036609 |
| homeostatic | 9dpa | 215.6308528 | 210.8339208 | 213.2323868 | -0.030393173 |
| homeostatic | 9dpa | 46.67008182 | 48.77793762 | 47.72400972 | 0.069807472 |
| homeostatic | 9dpa | 32.80600649 | 42.00828283 | 37.40714466 | 0.356942206 |
| homeostatic | 9dpa | 42.22082663 | 40.82527709 | 41.52305186 | -0.036692959 |
| homeostatic | 9dpa | 617.9279707 | 607.5633431 | 612.7456569 | -0.024876568 |
| homeostatic | 9dpa | 18.66692606 | 15.89471534 | 17.2808207 | -0.230609034 |
| homeostatic | 9dpa | 24.37091932 | 27.62970358 | 26.00031145 | 0.176961364 |
| homeostatic | 9dpa | 145.4528144 | 150.7594013 | 148.1061078 | 0.049260885 |
| homeostatic | 9dpa | 187.7000017 | 194.0797526 | 190.8898771 | 0.043573929 |
| homeostatic | 9dpa | 48.41373758 | 46.62676652 | 47.52025205 | -0.053074859 |
| homeostatic | 9dpa | 19.69073721 | 14.58610317 | 17.13842019 | -0.433683609 |
| homeostatic | 9dpa | 27.82591752 | 26.92786429 | 27.3768909 | -0.061354911 |
| homeostatic | 9dpa | 23.93051507 | 25.50609838 | 24.71830673 | 0.100849999 |
| homeostatic | 9dpa | 61.76344254 | 79.50495995 | 70.63420124 | 0.364243014 |
| homeostatic | 9dpa | 42.73156075 | 40.66116648 | 41.69636362 | -0.076166744 |
| homeostatic | 9dpa | 121.3311597 | 127.1350266 | 124.2330932 | 0.068851174 |
| homeostatic | 9dpa | 84.44707046 | 76.26110597 | 80.35408821 | -0.147300968 |
| homeostatic | 9dpa | 80.89561579 | 89.29550076 | 85.09555827 | 0.14457794 |
| homeostatic | 9dpa | 82.60675623 | 96.36581664 | 89.48628644 | 0.222965319 |
| homeostatic | 9dpa | 183591.1059 | 180677.8248 | 182134.4653 | -0.02307728 |
| homeostatic | 9dpa | 21.64792079 | 16.05716808 | 18.85254443 | -0.432978343 |
| homeostatic | 9dpa | 28.00992638 | 30.91110821 | 29.46051729 | 0.143039182 |
| homeostatic | 9dpa | 61.30796909 | 52.19007916 | 56.74902412 | -0.234733242 |
| homeostatic | 9dpa | 112.350103 | 117.2614703 | 114.8057866 | 0.060231905 |
| homeostatic | 9dpa | 65.5001001 | 84.12356649 | 74.81183329 | 0.36043204 |
| homeostatic | 9dpa | 66.8463589 | 77.65382262 | 72.25009076 | 0.216022533 |
| homeostatic | 9dpa | 1023.12784 | 1033.263153 | 1028.195496 | 0.013591615 |
| homeostatic | 9dpa | 36.0630155 | 35.16139203 | 35.61220376 | -0.040315458 |
| homeostatic | 9dpa | 165.6352085 | 171.3434455 | 168.489327 | 0.048703092 |
| homeostatic | 9dpa | 44.28975004 | 41.89390279 | 43.09182642 | -0.082108111 |

| | | | | | |
|---|---|---|---|---|---|
| homeostatic | 9dpa | 10.57212079 | 14.25083113 | 12.41147596 | 0.43298329 |
| homeostatic | 9dpa | 47.78745392 | 49.44020958 | 48.61383175 | 0.057545262 |
| homeostatic | 9dpa | 54.73395178 | 52.14486661 | 53.43940919 | -0.075969239 |
| homeostatic | 9dpa | 48.99682515 | 47.06282703 | 48.02982609 | -0.051459679 |
| homeostatic | 9dpa | 58.64171609 | 61.34067988 | 59.99119799 | 0.057597593 |
| homeostatic | 9dpa | 72.20376017 | 84.35438555 | 78.27907286 | 0.224480275 |
| homeostatic | 9dpa | 239.7675799 | 247.611631 | 243.6896054 | 0.042996287 |
| homeostatic | 9dpa | 598.5069939 | 588.9081261 | 593.70756 | -0.025894707 |
| homeostatic | 9dpa | 103.979719 | 107.3427897 | 105.6612544 | 0.040377222 |
| homeostatic | 9dpa | 116.445402 | 111.9262295 | 114.1858157 | -0.05038995 |
| homeostatic | 9dpa | 271.5835708 | 269.8959849 | 270.7397779 | -0.012321892 |
| homeostatic | 9dpa | 29.09737048 | 27.43556423 | 28.26646735 | -0.09126257 |
| homeostatic | 9dpa | 23.10292759 | 22.36976667 | 22.73634713 | -0.069084834 |
| homeostatic | 9dpa | 53.13748938 | 57.2182235 | 55.17785644 | 0.101059469 |
| homeostatic | 9dpa | 26.1001651 | 33.62177945 | 29.86097228 | 0.364413723 |
| homeostatic | 9dpa | 26.1001651 | 33.62177945 | 29.86097228 | 0.364413723 |
| homeostatic | 9dpa | 34.23335729 | 29.52098025 | 31.87716877 | -0.211207657 |
| homeostatic | 9dpa | 20.99262283 | 19.6193009 | 20.30596186 | -0.098843685 |
| homeostatic | 9dpa | 78.76011525 | 76.99355866 | 77.87683696 | -0.041592806 |
| homeostatic | 9dpa | 21.53661814 | 24.08055722 | 22.80858768 | 0.157855229 |
| homeostatic | 9dpa | 33.04607271 | 30.12622694 | 31.58614983 | -0.13253478 |
| homeostatic | 9dpa | 18.70706867 | 24.05811055 | 21.38258961 | 0.36199504 |
| homeostatic | 9dpa | 367.772785 | 363.0249959 | 365.3988905 | -0.011321921 |
| homeostatic | 9dpa | 775.7898588 | 786.4106801 | 781.1002695 | 0.021784497 |
| homeostatic | 9dpa | 485.4940519 | 470.1735087 | 477.8337803 | -0.046719069 |
| homeostatic | 9dpa | 34.19364916 | 31.01507704 | 32.6043631 | -0.145059176 |
| homeostatic | 9dpa | 542.0858009 | 549.0495262 | 545.5676636 | 0.018149342 |
| homeostatic | 9dpa | 44.75182313 | 43.5683964 | 44.16010976 | -0.033326946 |
| homeostatic | 9dpa | 32.45061603 | 26.74828626 | 29.59945115 | -0.278343129 |
| homeostatic | 9dpa | 9.706701443 | 13.07325447 | 11.38997796 | 0.430469457 |
| homeostatic | 9dpa | 35.57457379 | 30.78943013 | 33.18200196 | -0.204892346 |
| homeostatic | 9dpa | 145.2150976 | 141.1694416 | 143.1922696 | -0.045986554 |
| homeostatic | 9dpa | 65.58816468 | 68.32150088 | 66.95483278 | 0.047671395 |
| homeostatic | 9dpa | 152.3325392 | 155.7308634 | 154.0317013 | 0.031624816 |
| homeostatic | 9dpa | 433.5507501 | 424.1300946 | 428.8404224 | -0.033191573 |
| homeostatic | 9dpa | 41.95030343 | 40.45528478 | 41.20279411 | -0.039060355 |
| homeostatic | 9dpa | 20.78574908 | 22.84911069 | 21.81742988 | 0.134308352 |
| homeostatic | 9dpa | 42.17402613 | 34.7629792 | 38.46850267 | -0.278097045 |
| homeostatic | 9dpa | 96.70199355 | 99.79985826 | 98.2509259 | 0.048013618 |
| homeostatic | 9dpa | 118.5870006 | 117.2277627 | 117.9073816 | -0.02168885 |
| homeostatic | 9dpa | 45.3639433 | 52.84105559 | 49.10249944 | 0.220312892 |
| homeostatic | 9dpa | 28.11578462 | 26.51806643 | 27.31692553 | -0.075535945 |
| homeostatic | 9dpa | 49.69838321 | 40.96876411 | 45.33357366 | -0.278345743 |
| homeostatic | 9dpa | 45.0486456 | 44.12513239 | 44.58688899 | -0.034954275 |
| homeostatic | 9dpa | 64.88909487 | 78.86445203 | 71.87677345 | 0.282007655 |

| | | | | | |
|---|---|---|---|---|---|
| homeostatic | 9dpa | 26.47368717 | 30.84748123 | 28.6605842 | 0.222832377 |
| homeostatic | 9dpa | 916.7386089 | 906.841871 | 911.7902399 | -0.01819176 |
| homeostatic | 9dpa | 23.34501761 | 18.24558822 | 20.79530291 | -0.353993638 |
| homeostatic | 9dpa | 81.8055081 | 86.79510098 | 84.30030454 | 0.084394633 |
| homeostatic | 9dpa | 23.06428311 | 27.94073962 | 25.50251136 | 0.276124563 |
| homeostatic | 9dpa | 45.25730394 | 47.55250547 | 46.40490471 | 0.069851364 |
| homeostatic | 9dpa | 60.57728588 | 68.38944484 | 64.48336536 | 0.175251623 |
| homeostatic | 9dpa | 16.03883691 | 11.9290238 | 13.98393035 | -0.42799125 |
| homeostatic | 9dpa | 174.2263383 | 168.6584048 | 171.4423715 | -0.050412177 |
| homeostatic | 9dpa | 73.31248202 | 64.16897881 | 68.74073042 | -0.193415555 |
| homeostatic | 9dpa | 129.9881827 | 96.71479352 | 113.3514881 | -0.42646249 |
| homeostatic | 9dpa | 62.87210632 | 59.68716402 | 61.27963517 | -0.07853976 |
| homeostatic | 9dpa | 46.98355777 | 54.76821191 | 50.87588484 | 0.221894102 |
| homeostatic | 9dpa | 105.9261945 | 91.55743896 | 98.74181675 | -0.209677812 |
| homeostatic | 9dpa | 18.88919749 | 24.27438455 | 21.58179102 | 0.361594436 |
| homeostatic | 9dpa | 29.19860117 | 28.10882977 | 28.65371547 | -0.058725997 |
| homeostatic | 9dpa | 66497.50584 | 67844.72458 | 67171.11521 | 0.028959028 |
| homeostatic | 9dpa | 21721.6868 | 21279.37965 | 21500.53323 | -0.029605763 |
| homeostatic | 9dpa | 73.19029266 | 71.15023702 | 72.17026484 | -0.036202984 |
| homeostatic | 9dpa | 36.08309413 | 33.79471829 | 34.93890621 | -0.088869059 |
| homeostatic | 9dpa | 39.09036529 | 32.38982118 | 35.74009323 | -0.269612485 |
| homeostatic | 9dpa | 78.10441007 | 77.17367418 | 77.63904212 | -0.025706107 |
| homeostatic | 9dpa | 66.14304586 | 69.97635448 | 68.05970017 | 0.076848164 |
| homeostatic | 9dpa | 207.1167937 | 212.3596191 | 209.7382064 | 0.040671131 |
| homeostatic | 9dpa | 149.6440783 | 156.5068677 | 153.075473 | 0.06640695 |
| homeostatic | 9dpa | 30.60606186 | 34.02554355 | 32.3158027 | 0.156464729 |
| homeostatic | 9dpa | 7402.009207 | 7323.115261 | 7362.562234 | -0.01512161 |
| homeostatic | 9dpa | 55.83910885 | 53.68526591 | 54.76218738 | -0.040267234 |
| homeostatic | 9dpa | 35.647716 | 37.35680386 | 36.50225993 | 0.049000138 |
| homeostatic | 9dpa | 41.70987119 | 48.43653111 | 45.07320115 | 0.216604503 |
| homeostatic | 9dpa | 9.737479679 | 13.06608922 | 11.40178445 | 0.426050543 |
| homeostatic | 9dpa | 239.5094956 | 234.8670194 | 237.1882575 | -0.02771679 |
| homeostatic | 9dpa | 28.84126833 | 38.71214537 | 33.77670685 | 0.424588927 |
| homeostatic | 9dpa | 420.5012461 | 425.3556381 | 422.9284421 | 0.014133902 |
| homeostatic | 9dpa | 1498.446562 | 1560.764305 | 1529.605434 | 0.058728019 |
| homeostatic | 9dpa | 44.92084776 | 43.10074236 | 44.01079506 | -0.051540874 |
| homeostatic | 9dpa | 22.6566312 | 24.11109943 | 23.38386532 | 0.09176735 |
| homeostatic | 9dpa | 49.84046775 | 53.04447347 | 51.44247061 | 0.088114594 |
| homeostatic | 9dpa | 44.59139511 | 34.97892495 | 39.78516003 | -0.350126527 |
| homeostatic | 9dpa | 39.8241097 | 38.24791026 | 39.03600998 | -0.043681133 |
| homeostatic | 9dpa | 33.37162683 | 34.48738284 | 33.92950483 | 0.053514269 |
| homeostatic | 9dpa | 65.73106175 | 79.56676278 | 72.64891226 | 0.275508805 |
| homeostatic | 9dpa | 17.74939692 | 13.2081736 | 15.47878526 | -0.424434025 |
| homeostatic | 9dpa | 16.91243812 | 21.67529163 | 19.29386487 | 0.356546307 |
| homeostatic | 9dpa | 37.68634553 | 40.19210864 | 38.93922708 | 0.088567369 |

| | | | | | |
|---|---|---|---|---|---|
| homeostatic | 9dpa | 29.36024608 | 32.32169649 | 30.84097129 | 0.142144076 |
| homeostatic | 9dpa | 372.0855766 | 368.1319933 | 370.108785 | -0.013018914 |
| homeostatic | 9dpa | 991.9172965 | 995.8952849 | 993.9062907 | 0.008477841 |
| homeostatic | 9dpa | 16.68210846 | 20.27129434 | 18.4767014 | 0.280435215 |
| homeostatic | 9dpa | 20.20768474 | 16.59756745 | 18.4026261 | -0.283071748 |
| homeostatic | 9dpa | 432.7907001 | 449.7169157 | 441.2538079 | 0.054111344 |
| homeostatic | 9dpa | 50.6829946 | 48.27965506 | 49.48132483 | -0.06445326 |
| homeostatic | 9dpa | 13.91774718 | 10.35192868 | 12.13483793 | -0.423591103 |
| homeostatic | 9dpa | 138.6293813 | 144.4595839 | 141.5444826 | 0.05961199 |
| homeostatic | 9dpa | 8298.174109 | 8223.543281 | 8260.858695 | -0.012856093 |
| homeostatic | 9dpa | 38.56539915 | 41.97333326 | 40.26936621 | 0.11920432 |
| homeostatic | 9dpa | 34.38945654 | 46.05067281 | 40.22006468 | 0.422042316 |
| homeostatic | 9dpa | 40.12862792 | 36.20746003 | 38.16804398 | -0.146901334 |
| homeostatic | 9dpa | 710.8525458 | 724.6492204 | 717.7508831 | 0.029486158 |
| homeostatic | 9dpa | 94.87637029 | 99.58791964 | 97.23214497 | 0.070163635 |
| homeostatic | 9dpa | 18.2292416 | 22.15583493 | 20.19253827 | 0.281217809 |
| homeostatic | 9dpa | 305.0558755 | 298.2632833 | 301.6595794 | -0.030854455 |
| homeostatic | 9dpa | 88.34996809 | 72.88151767 | 80.61574288 | -0.277584385 |
| homeostatic | 9dpa | 48.60426433 | 45.36639887 | 46.9853316 | -0.103039519 |
| homeostatic | 9dpa | 42.21080636 | 43.36190532 | 42.78635584 | 0.042120343 |
| homeostatic | 9dpa | 31.17104296 | 33.19869052 | 32.18486674 | 0.086707941 |
| homeostatic | 9dpa | 47.08508877 | 36.93916514 | 42.01212695 | -0.350664665 |
| homeostatic | 9dpa | 102.8749213 | 101.9261155 | 102.4005184 | -0.01974836 |
| homeostatic | 9dpa | 20.48247307 | 23.71241541 | 22.09744424 | 0.212349295 |
| homeostatic | 9dpa | 164.5307185 | 182.2065993 | 173.3686589 | 0.146575484 |
| homeostatic | 9dpa | 56.67269743 | 59.46948767 | 58.07109255 | 0.065449135 |
| homeostatic | 9dpa | 50.57988917 | 61.37375689 | 55.97682303 | 0.278786001 |
| homeostatic | 9dpa | 192.8690193 | 184.7751104 | 188.8220648 | -0.06311178 |
| homeostatic | 9dpa | 64.11232061 | 66.40097242 | 65.25664651 | 0.049606493 |
| homeostatic | 9dpa | 77.71904157 | 81.85641194 | 79.78772676 | 0.07371965 |
| homeostatic | 9dpa | 68.0757865 | 53.26126317 | 60.66852483 | -0.353886683 |
| homeostatic | 9dpa | 77.06134451 | 60.20284699 | 68.63209575 | -0.356935482 |
| homeostatic | 9dpa | 41.87648158 | 34.48268218 | 38.17958188 | -0.281791799 |
| homeostatic | 9dpa | 272.9326217 | 286.8198536 | 279.8762377 | 0.069836752 |
| homeostatic | 9dpa | 47.7601335 | 53.31498547 | 50.53755949 | 0.156716625 |
| homeostatic | 9dpa | 21.0138888 | 24.25866961 | 22.63627921 | 0.207140244 |
| homeostatic | 9dpa | 21.87899737 | 24.35384344 | 23.1164204 | 0.15628139 |
| homeostatic | 9dpa | 52.93802356 | 51.01081602 | 51.97441979 | -0.044734733 |
| homeostatic | 9dpa | 19.87496343 | 15.51830861 | 17.69663602 | -0.360305082 |
| homeostatic | 9dpa | 29.27955801 | 35.40793848 | 32.34374824 | 0.272977687 |
| homeostatic | 9dpa | 16.93922474 | 14.65907256 | 15.79914865 | -0.210799764 |
| homeostatic | 9dpa | 36.75486538 | 36.15525709 | 36.45506123 | -0.034039417 |
| homeostatic | 9dpa | 10.53870442 | 14.0749581 | 12.30683126 | 0.420388604 |
| homeostatic | 9dpa | 12.55531953 | 9.390933632 | 10.97312658 | -0.420524964 |
| homeostatic | 9dpa | 125.5962559 | 120.513029 | 123.0546425 | -0.05683196 |

| | | | | | |
|---|---|---|---|---|---|
| homeostatic | 9dpa | 28.80702387 | 25.42816279 | 27.11759333 | -0.173419549 |
| homeostatic | 9dpa | 29.39627345 | 28.15057638 | 28.77342491 | -0.067093274 |
| homeostatic | 9dpa | 114.467945 | 117.7674452 | 116.1176951 | 0.036363168 |
| homeostatic | 9dpa | 69.00993102 | 63.23669476 | 66.12331289 | -0.127214588 |
| homeostatic | 9dpa | 56.18000684 | 46.43968435 | 51.3098456 | -0.275223358 |
| homeostatic | 9dpa | 18.41772707 | 14.3871392 | 16.40243313 | -0.357557105 |
| homeostatic | 9dpa | 178.1691162 | 158.7145438 | 168.44183 | -0.166852321 |
| homeostatic | 9dpa | 78.92173479 | 76.60173165 | 77.76173322 | -0.041537506 |
| homeostatic | 9dpa | 95.11844035 | 98.95525054 | 97.03684544 | 0.059703144 |
| homeostatic | 9dpa | 65.75991581 | 69.16518349 | 67.46254965 | 0.073274664 |
| homeostatic | 9dpa | 86.88217495 | 83.76288938 | 85.32253216 | -0.048158103 |
| homeostatic | 9dpa | 1414.967648 | 1431.50134 | 1423.234494 | 0.015984732 |
| homeostatic | 9dpa | 27.41640707 | 25.96006767 | 26.68823737 | -0.086866482 |
| homeostatic | 9dpa | 63.33603454 | 61.16082873 | 62.24843164 | -0.058175078 |
| homeostatic | 9dpa | 84.0386073 | 80.6112264 | 82.32491685 | -0.066378726 |
| homeostatic | 9dpa | 46.09577094 | 50.67532276 | 48.38554685 | 0.136986632 |
| homeostatic | 9dpa | 42.82919951 | 37.30205048 | 40.065625 | -0.198624449 |
| homeostatic | 9dpa | 381.1589294 | 378.538267 | 379.8485982 | -0.015260129 |
| homeostatic | 9dpa | 51.41605597 | 49.08630991 | 50.25118294 | -0.067394646 |
| homeostatic | 9dpa | 56.46570041 | 46.61776528 | 51.54173285 | -0.274673953 |
| homeostatic | 9dpa | 50.62025786 | 48.69827486 | 49.65926636 | -0.056354281 |
| homeostatic | 9dpa | 146.0503567 | 139.4457417 | 142.7480492 | -0.06698385 |
| homeostatic | 9dpa | 47.48555805 | 45.99336749 | 46.73946277 | -0.04078275 |
| homeostatic | 9dpa | 1279.135678 | 1271.129945 | 1275.132811 | -0.008085757 |
| homeostatic | 9dpa | 438.1225819 | 383.2137529 | 410.6681674 | -0.193443162 |
| homeostatic | 9dpa | 26.43030199 | 35.24422901 | 30.8372655 | 0.416407943 |
| homeostatic | 9dpa | 53.46022875 | 54.73045364 | 54.09534119 | 0.040861165 |
| homeostatic | 9dpa | 44.89532808 | 43.8088508 | 44.35208944 | -0.028920452 |
| homeostatic | 9dpa | 47.74302081 | 41.12132925 | 44.43217503 | -0.217462191 |
| homeostatic | 9dpa | 101.9791389 | 97.21568522 | 99.59741208 | -0.074279559 |
| homeostatic | 9dpa | 426.7659035 | 437.8894986 | 432.3277011 | 0.036473895 |
| homeostatic | 9dpa | 99.40792262 | 82.15808397 | 90.78300329 | -0.274556658 |
| homeostatic | 9dpa | 36.45395639 | 34.47090306 | 35.46242973 | -0.085883189 |
| homeostatic | 9dpa | 21.362609 | 19.17028522 | 20.26644711 | -0.155138904 |
| homeostatic | 9dpa | 171.7195581 | 179.7987532 | 175.7591556 | 0.067415094 |
| homeostatic | 9dpa | 73.5948999 | 63.5635836 | 68.57924175 | -0.212737062 |
| homeostatic | 9dpa | 260.1621151 | 256.9699118 | 258.5660134 | -0.017707346 |
| homeostatic | 9dpa | 46.45976667 | 40.42171231 | 43.44073949 | -0.201380978 |
| homeostatic | 9dpa | 563.9746566 | 569.4662259 | 566.7204412 | 0.014493953 |
| homeostatic | 9dpa | 36.55498897 | 35.88531897 | 36.22015397 | -0.043563469 |
| homeostatic | 9dpa | 1713.141526 | 1734.936074 | 1724.0388 | 0.01930088 |
| homeostatic | 9dpa | 171.8016218 | 160.1001421 | 165.950882 | -0.101738639 |
| homeostatic | 9dpa | 36.60874661 | 34.08349864 | 35.34612262 | -0.099208989 |
| homeostatic | 9dpa | 37.75623422 | 42.50619402 | 40.13121412 | 0.17076441 |
| homeostatic | 9dpa | 211.0945703 | 207.7863642 | 209.4404672 | -0.016567215 |

| | | | | | |
|---|---|---|---|---|---|
| homeostatic | 9dpa | 49.24382581 | 62.48415966 | 55.86399273 | 0.344266527 |
| homeostatic | 9dpa | 51.40190474 | 44.588778 | 47.99534137 | -0.204132179 |
| homeostatic | 9dpa | 3602.638848 | 3648.331024 | 3625.484936 | 0.018099971 |
| homeostatic | 9dpa | 47.98293673 | 46.02133455 | 47.00213564 | -0.071097687 |
| homeostatic | 9dpa | 77.84491612 | 69.81632767 | 73.83062189 | -0.155775332 |
| homeostatic | 9dpa | 148.2686687 | 143.388689 | 145.8286789 | -0.046657445 |
| homeostatic | 9dpa | 26.85284873 | 20.16948173 | 23.51116523 | -0.414714542 |
| homeostatic | 9dpa | 837.2469969 | 850.0282473 | 843.6376221 | 0.021311959 |
| homeostatic | 9dpa | 47.26102798 | 50.53018323 | 48.89560561 | 0.10106683 |
| homeostatic | 9dpa | 12531.68327 | 12364.52926 | 12448.10626 | -0.01935047 |
| homeostatic | 9dpa | 16.64262857 | 12.997511 | 14.82006979 | -0.356115989 |
| homeostatic | 9dpa | 13265.76744 | 13081.92696 | 13173.8472 | -0.019978379 |
| homeostatic | 9dpa | 31.51299689 | 29.52450192 | 30.51874941 | -0.092272747 |
| homeostatic | 9dpa | 86.13080947 | 94.79740172 | 90.4641056 | 0.13840193 |
| homeostatic | 9dpa | 108.1658288 | 104.9647589 | 106.5652938 | -0.047486667 |
| homeostatic | 9dpa | 36.36685857 | 31.62445926 | 33.99565892 | -0.199789412 |
| homeostatic | 9dpa | 24.11728334 | 26.73966813 | 25.42847574 | 0.150241216 |
| homeostatic | 9dpa | 40.13885313 | 50.93260462 | 45.53572887 | 0.342940587 |
| homeostatic | 9dpa | 26.10128021 | 28.57586412 | 27.33857216 | 0.136551371 |
| homeostatic | 9dpa | 63.15760226 | 52.39774922 | 57.77767574 | -0.270253055 |
| homeostatic | 9dpa | 104.3213144 | 121.3892928 | 112.8553036 | 0.219319797 |
| homeostatic | 9dpa | 23.43859982 | 19.52936285 | 21.48398134 | -0.26252833 |
| homeostatic | 9dpa | 65.76751843 | 51.76982628 | 58.76867236 | -0.345390177 |
| homeostatic | 9dpa | 254.8019086 | 250.3237093 | 252.5628089 | -0.026096386 |
| homeostatic | 9dpa | 240.0877535 | 216.8404719 | 228.4641127 | -0.146489445 |
| homeostatic | 9dpa | 102.2028994 | 105.6305756 | 103.9167375 | 0.044095824 |
| homeostatic | 9dpa | 4013.193239 | 4043.09729 | 4028.145264 | 0.010213078 |
| homeostatic | 9dpa | 63.10009068 | 64.09209736 | 63.59609402 | 0.032021094 |
| homeostatic | 9dpa | 108.8446795 | 106.1465996 | 107.4956395 | -0.045651581 |
| homeostatic | 9dpa | 81.61409868 | 78.76542403 | 80.18976136 | -0.042287594 |
| homeostatic | 9dpa | 27.47953803 | 34.88744254 | 31.18349029 | 0.344364781 |
| homeostatic | 9dpa | 50.32041205 | 51.79143386 | 51.05592295 | 0.029274183 |
| homeostatic | 9dpa | 27.80416655 | 30.253472 | 29.02881928 | 0.126992645 |
| homeostatic | 9dpa | 75.58003996 | 76.84894008 | 76.21449002 | 0.032581681 |
| homeostatic | 9dpa | 57.98793681 | 56.50173641 | 57.24483661 | -0.040541321 |
| homeostatic | 9dpa | 40.64638418 | 43.13986711 | 41.89312564 | 0.077162675 |
| homeostatic | 9dpa | 221.2242302 | 216.2473483 | 218.7357892 | -0.031508325 |
| homeostatic | 9dpa | 51.19132174 | 38.4771022 | 44.83421197 | -0.411424656 |
| homeostatic | 9dpa | 21.37678167 | 22.94942175 | 22.16310171 | 0.108670612 |
| homeostatic | 9dpa | 33.34500388 | 35.76617078 | 34.55558733 | 0.101067444 |
| homeostatic | 9dpa | 70.75069956 | 73.19942082 | 71.97506019 | 0.047536675 |
| homeostatic | 9dpa | 72.35308123 | 74.50434681 | 73.42871402 | 0.030209974 |
| homeostatic | 9dpa | 34.15127906 | 35.73621431 | 34.94374668 | 0.065644066 |
| homeostatic | 9dpa | 100.4208162 | 91.04522746 | 95.73302185 | -0.140660235 |
| homeostatic | 9dpa | 46.43702259 | 49.50872979 | 47.97287619 | 0.086042465 |

| | | | | | |
|---|---|---|---|---|---|
| homeostatic | 9dpa | 30.10813802 | 25.03336837 | 27.5707532 | -0.268904517 |
| homeostatic | 9dpa | 78.89979914 | 75.74419419 | 77.32199666 | -0.059979568 |
| homeostatic | 9dpa | 390.0445426 | 384.6068458 | 387.3256942 | -0.022554011 |
| homeostatic | 9dpa | 65.71317202 | 68.92641201 | 67.31979202 | 0.069654389 |
| homeostatic | 9dpa | 63.43974464 | 55.05690879 | 59.24832671 | -0.20413204 |
| homeostatic | 9dpa | 160.3752482 | 138.8679495 | 149.6215988 | -0.207873765 |
| homeostatic | 9dpa | 54.21167169 | 57.56997238 | 55.89082204 | 0.079253256 |
| homeostatic | 9dpa | 98.28536547 | 94.9231329 | 96.60424918 | -0.052012507 |
| homeostatic | 9dpa | 45.76196915 | 40.79428388 | 43.27812652 | -0.165522823 |
| homeostatic | 9dpa | 19.38800071 | 25.75031793 | 22.56915932 | 0.409771136 |
| homeostatic | 9dpa | 132.0327273 | 130.7275619 | 131.3801446 | -0.018870197 |
| homeostatic | 9dpa | 2141.258771 | 2158.169815 | 2149.714293 | 0.010070858 |
| homeostatic | 9dpa | 16.79193682 | 13.87761846 | 15.33477764 | -0.279777975 |
| homeostatic | 9dpa | 289.9931658 | 301.1565764 | 295.5748711 | 0.054491642 |
| homeostatic | 9dpa | 43.56238959 | 55.06886076 | 49.31562517 | 0.339059274 |
| homeostatic | 9dpa | 128.7774396 | 142.358637 | 135.5680383 | 0.145035528 |
| homeostatic | 9dpa | 27.22977763 | 32.72641048 | 29.97809405 | 0.265748352 |
| homeostatic | 9dpa | 21.89440087 | 26.28980713 | 24.092104 | 0.263599261 |
| homeostatic | 9dpa | 1579.690682 | 1558.157668 | 1568.924175 | -0.018579575 |
| homeostatic | 9dpa | 260.5476387 | 249.0991046 | 254.8233717 | -0.064639535 |
| homeostatic | 9dpa | 219.1542066 | 221.5287558 | 220.3414812 | 0.019476889 |
| homeostatic | 9dpa | 425.2166048 | 421.9683934 | 423.5924991 | -0.014722194 |
| homeostatic | 9dpa | 30.86497499 | 32.13282094 | 31.49889796 | 0.071209495 |
| homeostatic | 9dpa | 406.7114329 | 400.9093376 | 403.8103852 | -0.016426238 |
| homeostatic | 9dpa | 69.75342735 | 66.70092898 | 68.22717817 | -0.070763139 |
| homeostatic | 9dpa | 90.09191719 | 84.49958943 | 87.29575331 | -0.094695102 |
| homeostatic | 9dpa | 31.10670831 | 32.91174201 | 32.00922516 | 0.083514293 |
| homeostatic | 9dpa | 23.77545499 | 25.56944982 | 24.6724524 | 0.09284708 |
| homeostatic | 9dpa | 220.6053331 | 252.0070524 | 236.3061927 | 0.191728074 |
| homeostatic | 9dpa | 25.41300607 | 26.68550491 | 26.04925549 | 0.057978246 |
| homeostatic | 9dpa | 29.79968406 | 27.88845377 | 28.84406891 | -0.083965985 |
| homeostatic | 9dpa | 48.20144485 | 47.10313265 | 47.65228875 | -0.040798603 |
| homeostatic | 9dpa | 41.64772453 | 38.10617655 | 39.87695054 | -0.129879356 |
| homeostatic | 9dpa | 119.870811 | 116.6743533 | 118.2725822 | -0.042824041 |
| homeostatic | 9dpa | 137.3723897 | 127.8333668 | 132.6028782 | -0.103184114 |
| homeostatic | 9dpa | 126.6950563 | 167.9676702 | 147.3313632 | 0.406750328 |
| homeostatic | 9dpa | 38.95773697 | 35.23792269 | 37.09782983 | -0.144496506 |
| homeostatic | 9dpa | 16.69282231 | 22.14606918 | 19.41944574 | 0.407533953 |
| homeostatic | 9dpa | 108.1818104 | 111.6495296 | 109.91567 | 0.041727502 |
| homeostatic | 9dpa | 50.25578108 | 45.44943674 | 47.85260891 | -0.145675917 |
| homeostatic | 9dpa | 18.99997683 | 20.81964656 | 19.90981169 | 0.130964992 |
| homeostatic | 9dpa | 98.93851417 | 86.14891606 | 92.54371511 | -0.199045419 |
| homeostatic | 9dpa | 108.108415 | 89.88034159 | 98.9943783 | -0.266515056 |
| homeostatic | 9dpa | 177.9044197 | 181.9120011 | 179.9082104 | 0.025782834 |
| homeostatic | 9dpa | 47.7363907 | 49.87633899 | 48.80636485 | 0.063993358 |

| | | | | | |
|---|---|---|---|---|---|
| homeostatic | 9dpa | 810.1278435 | 804.606655 | 807.3672492 | -0.008300528 |
| homeostatic | 9dpa | 36.65328475 | 40.52205857 | 38.58767166 | 0.145730022 |
| homeostatic | 9dpa | 1517.066903 | 1530.850841 | 1523.958872 | 0.014532243 |
| homeostatic | 9dpa | 66.3280496 | 69.30622309 | 67.81713635 | 0.069668901 |
| homeostatic | 9dpa | 149.1297992 | 159.1853287 | 154.1575639 | 0.092501968 |
| homeostatic | 9dpa | 22.69738967 | 27.19568738 | 24.94653853 | 0.259588957 |
| homeostatic | 9dpa | 15.90822626 | 21.08627636 | 18.49725131 | 0.404351466 |
| homeostatic | 9dpa | 375.347532 | 372.3475321 | 373.847532 | -0.011002313 |
| homeostatic | 9dpa | 28.31637997 | 31.48535041 | 29.90086519 | 0.150246385 |
| homeostatic | 9dpa | 112.2705554 | 101.9464169 | 107.1084862 | -0.140061913 |
| homeostatic | 9dpa | 32.73440631 | 32.11230249 | 32.4233544 | -0.034259273 |
| homeostatic | 9dpa | 127.6582777 | 110.7707963 | 119.214537 | -0.204854554 |
| homeostatic | 9dpa | 104.2269884 | 100.7651382 | 102.4960633 | -0.055960313 |
| homeostatic | 9dpa | 130.8698686 | 113.0465804 | 121.9582245 | -0.211867961 |
| homeostatic | 9dpa | 50.11351923 | 53.20384522 | 51.65868222 | 0.088652806 |
| homeostatic | 9dpa | 44.46428184 | 42.53982013 | 43.50205099 | -0.060212955 |
| homeostatic | 9dpa | 143.0928563 | 152.6223842 | 147.8576202 | 0.093730822 |
| homeostatic | 9dpa | 199.4013863 | 210.431778 | 204.9165821 | 0.077905089 |
| homeostatic | 9dpa | 39.50194722 | 45.19647328 | 42.34921025 | 0.194363958 |
| homeostatic | 9dpa | 95.7954964 | 109.8044641 | 102.7999802 | 0.197377992 |
| homeostatic | 9dpa | 17.52746342 | 23.17792364 | 20.35269353 | 0.402803421 |
| homeostatic | 9dpa | 40.2371147 | 35.00275532 | 37.61993501 | -0.199493643 |
| homeostatic | 9dpa | 22.11401887 | 16.69665915 | 19.40533901 | -0.402558988 |
| homeostatic | 9dpa | 154.0733818 | 159.8124256 | 156.9429037 | 0.056596269 |
| homeostatic | 9dpa | 31.11249735 | 33.09523239 | 32.10386487 | 0.088093279 |
| homeostatic | 9dpa | 41.13200543 | 36.02852327 | 38.58026435 | -0.191331946 |
| homeostatic | 9dpa | 28.44039154 | 29.56074579 | 29.00056867 | 0.051046395 |
| homeostatic | 9dpa | 143.0131314 | 132.9864846 | 137.999808 | -0.106120373 |
| homeostatic | 9dpa | 41.74367082 | 45.52997052 | 43.63682067 | 0.12645755 |
| homeostatic | 9dpa | 156.0896896 | 154.4764057 | 155.2830477 | -0.017116695 |
| homeostatic | 9dpa | 60.28374043 | 61.71343438 | 60.9985874 | 0.035670295 |
| homeostatic | 9dpa | 1237.859498 | 1254.852437 | 1246.355968 | 0.018527819 |
| homeostatic | 9dpa | 24.94379963 | 18.88358979 | 21.91369471 | -0.401618689 |
| homeostatic | 9dpa | 66.46561273 | 60.18060653 | 63.32310963 | -0.141974884 |
| homeostatic | 9dpa | 66.46561273 | 60.18060653 | 63.32310963 | -0.141974884 |
| homeostatic | 9dpa | 73.90257111 | 74.97831724 | 74.44044417 | 0.03011174 |
| homeostatic | 9dpa | 194.5814652 | 200.0261186 | 197.3037919 | 0.041247952 |
| homeostatic | 9dpa | 119.2789498 | 123.3471749 | 121.3130623 | 0.049573803 |
| homeostatic | 9dpa | 474.4969518 | 489.2505911 | 481.8737715 | 0.042525026 |
| homeostatic | 9dpa | 129.7778156 | 121.6695866 | 125.7237011 | -0.092541426 |
| homeostatic | 9dpa | 41.91409091 | 40.92536876 | 41.41972984 | -0.047804861 |
| homeostatic | 9dpa | 27.2568967 | 28.93273152 | 28.09481411 | 0.079427678 |
| homeostatic | 9dpa | 33.14512223 | 32.38263924 | 32.76388074 | -0.046190768 |
| homeostatic | 9dpa | 35.56647359 | 39.50084884 | 37.53366121 | 0.152782827 |
| homeostatic | 9dpa | 22.92454252 | 24.34139116 | 23.63296684 | 0.07754789 |

| | | | | | |
|---|---|---|---|---|---|
| homeostatic | 9dpa | 51.04610659 | 52.68626109 | 51.86618384 | 0.037119854 |
| homeostatic | 9dpa | 17.22286837 | 20.52364607 | 18.87325722 | 0.25534481 |
| homeostatic | 9dpa | 43.22155981 | 38.69652502 | 40.95904242 | -0.157602675 |
| homeostatic | 9dpa | 124.0705872 | 131.6747982 | 127.8726927 | 0.086083795 |
| homeostatic | 9dpa | 55.03426592 | 49.99194574 | 52.51310583 | -0.141831016 |
| homeostatic | 9dpa | 61.30031143 | 63.29509 | 62.29770072 | 0.046602008 |
| homeostatic | 9dpa | 78.96506022 | 77.4734511 | 78.21925566 | -0.030755426 |
| homeostatic | 9dpa | 166.8258686 | 165.8412453 | 166.333557 | -0.017638167 |
| homeostatic | 9dpa | 191.2392745 | 198.6212246 | 194.9302495 | 0.053928254 |
| homeostatic | 9dpa | 43.47256279 | 41.44588182 | 42.45922231 | -0.075569813 |
| homeostatic | 9dpa | 27.87462278 | 26.50416339 | 27.18939308 | -0.074445448 |
| homeostatic | 9dpa | 32.3908593 | 33.32996789 | 32.86041359 | 0.035841816 |
| homeostatic | 9dpa | 138.6035545 | 136.8118592 | 137.7077068 | -0.0222707 |
| homeostatic | 9dpa | 28.72049205 | 31.65675754 | 30.18862479 | 0.14136831 |
| homeostatic | 9dpa | 119.3721286 | 116.4932485 | 117.9326885 | -0.041496129 |
| homeostatic | 9dpa | 53.64072364 | 42.59239211 | 48.11655787 | -0.332341571 |
| homeostatic | 9dpa | 104.2400175 | 102.2819909 | 103.2610042 | -0.028240919 |
| homeostatic | 9dpa | 24.68452916 | 28.36132341 | 26.52292628 | 0.20470996 |
| homeostatic | 9dpa | 80.81676715 | 90.95151829 | 85.88414272 | 0.168415496 |
| homeostatic | 9dpa | 254.7631781 | 256.1222307 | 255.4427044 | 0.013000438 |
| homeostatic | 9dpa | 53.42087838 | 42.28721935 | 47.85404886 | -0.337152787 |
| homeostatic | 9dpa | 73.22032072 | 84.93654229 | 79.07843151 | 0.214206451 |
| homeostatic | 9dpa | 9.873587355 | 13.0038837 | 11.43873553 | 0.399440515 |
| homeostatic | 9dpa | 43.5734297 | 46.21800356 | 44.89571663 | 0.080859859 |
| homeostatic | 9dpa | 1077.881322 | 1073.073401 | 1075.477362 | -0.009593292 |
| homeostatic | 9dpa | 55.32053679 | 47.95822353 | 51.63938016 | -0.206669499 |
| homeostatic | 9dpa | 36.77521188 | 35.92971374 | 36.35246281 | -0.034811178 |
| homeostatic | 9dpa | 10.57212079 | 13.91689795 | 12.24450937 | 0.39876327 |
| homeostatic | 9dpa | 829.844261 | 844.2334955 | 837.0388782 | 0.024088221 |
| homeostatic | 9dpa | 60.74479667 | 58.43162718 | 59.58821192 | -0.052558826 |
| homeostatic | 9dpa | 32.17078193 | 24.41170356 | 28.29124274 | -0.397432704 |
| homeostatic | 9dpa | 35.8515205 | 34.57711519 | 35.21431784 | -0.035876211 |
| homeostatic | 9dpa | 14.65744637 | 19.32457335 | 16.99100986 | 0.397591608 |
| homeostatic | 9dpa | 15.74277542 | 18.88836952 | 17.31557247 | 0.262408687 |
| homeostatic | 9dpa | 26.62409539 | 20.20394747 | 23.41402143 | -0.397054429 |
| homeostatic | 9dpa | 53.99493805 | 56.64939172 | 55.32216488 | 0.064487649 |
| homeostatic | 9dpa | 111.1999454 | 102.6127588 | 106.9063521 | -0.118475439 |
| homeostatic | 9dpa | 44.41161129 | 38.59614147 | 41.50387638 | -0.201591742 |
| homeostatic | 9dpa | 198.3747042 | 208.9777282 | 203.6762162 | 0.074415988 |
| homeostatic | 9dpa | 16.13376264 | 13.478256 | 14.80600932 | -0.258217577 |
| homeostatic | 9dpa | 18.05017091 | 14.32010599 | 16.18513845 | -0.332571986 |
| homeostatic | 9dpa | 93.98019566 | 92.16320919 | 93.07170243 | -0.029010143 |
| homeostatic | 9dpa | 2197.480029 | 2234.905515 | 2216.192772 | 0.024104602 |
| homeostatic | 9dpa | 1100.205429 | 1094.190354 | 1097.197891 | -0.009112231 |
| homeostatic | 9dpa | 38.28483667 | 37.6850142 | 37.98492544 | -0.043743366 |

| | | | | | |
|---|---|---|---|---|---|
| homeostatic | 9dpa | 37.27444427 | 38.71569715 | 37.99507071 | 0.053012175 |
| homeostatic | 9dpa | 44.64170369 | 49.234751 | 46.93822735 | 0.139725526 |
| homeostatic | 9dpa | 49.11960693 | 59.03266316 | 54.07613505 | 0.264126644 |
| homeostatic | 9dpa | 266.5047577 | 276.3277949 | 271.4162763 | 0.053898089 |
| homeostatic | 9dpa | 6299.808069 | 6262.792123 | 6281.300096 | -0.008564399 |
| homeostatic | 9dpa | 20.90354018 | 26.25825179 | 23.58089598 | 0.329578714 |
| homeostatic | 9dpa | 1222.06407 | 1207.807042 | 1214.935556 | -0.017718717 |
| homeostatic | 9dpa | 117.8861759 | 115.6654011 | 116.7757885 | -0.033432216 |
| homeostatic | 9dpa | 1615.823507 | 1586.485632 | 1601.154569 | -0.026930095 |
| homeostatic | 9dpa | 23.39629165 | 18.59464563 | 20.99546864 | -0.331662754 |
| homeostatic | 9dpa | 26.43030199 | 34.75796688 | 30.59413443 | 0.394684728 |
| homeostatic | 9dpa | 74.53021326 | 64.52438944 | 69.52730135 | -0.208481863 |
| homeostatic | 9dpa | 21.56599343 | 16.41455548 | 18.99027446 | -0.39487798 |
| homeostatic | 9dpa | 44.05281218 | 45.79684757 | 44.92482987 | 0.04177725 |
| homeostatic | 9dpa | 555.4187166 | 551.2107459 | 553.3147312 | -0.013022704 |
| homeostatic | 9dpa | 41.64383606 | 39.97125082 | 40.80754344 | -0.066988952 |
| homeostatic | 9dpa | 43.5872323 | 39.42958615 | 41.50840922 | -0.141025194 |
| homeostatic | 9dpa | 19.47495936 | 14.81647538 | 17.14571737 | -0.394480264 |
| homeostatic | 9dpa | 27.69752242 | 27.21367281 | 27.45559762 | -0.048182993 |
| homeostatic | 9dpa | 184.4271294 | 183.9185492 | 184.1728393 | -0.014857833 |
| homeostatic | 9dpa | 28.95171674 | 36.23323521 | 32.59247598 | 0.32446509 |
| homeostatic | 9dpa | 64.37392293 | 66.64745679 | 65.51068986 | 0.0467282 |
| homeostatic | 9dpa | 88.02167368 | 93.85677662 | 90.93922515 | 0.093868552 |
| homeostatic | 9dpa | 81.20905242 | 93.1070476 | 87.15805001 | 0.196995392 |
| homeostatic | 9dpa | 162.5268171 | 141.9276841 | 152.2272506 | -0.19516197 |
| homeostatic | 9dpa | 22.78856241 | 24.12747172 | 23.45801706 | 0.067174965 |
| homeostatic | 9dpa | 88.59933072 | 77.18555356 | 82.89244214 | -0.200065969 |
| homeostatic | 9dpa | 17.84688879 | 20.50422446 | 19.17555663 | 0.201263928 |
| homeostatic | 9dpa | 33.52213112 | 26.81955524 | 30.17084318 | -0.32124557 |
| homeostatic | 9dpa | 386.0644436 | 370.7941969 | 378.4293203 | -0.057501634 |
| homeostatic | 9dpa | 140.76769 | 135.7781177 | 138.2729038 | -0.056829342 |
| homeostatic | 9dpa | 39.90555322 | 30.38791966 | 35.14673644 | -0.391850618 |
| homeostatic | 9dpa | 13.85502904 | 18.19059156 | 16.0228103 | 0.392290105 |
| homeostatic | 9dpa | 53.08614341 | 49.96566578 | 51.5259046 | -0.082720431 |
| homeostatic | 9dpa | 42.46437645 | 44.29373732 | 43.37905689 | 0.066747159 |
| homeostatic | 9dpa | 214.3380398 | 205.2074673 | 209.7727535 | -0.060917257 |
| homeostatic | 9dpa | 87.52343252 | 84.30753171 | 85.91548211 | -0.058986449 |
| homeostatic | 9dpa | 121.2039706 | 110.9197817 | 116.0618762 | -0.127101995 |
| homeostatic | 9dpa | 32.72234958 | 28.57701388 | 30.64968173 | -0.197963587 |
| homeostatic | 9dpa | 53.09595091 | 55.9850579 | 54.54050441 | 0.07009997 |
| homeostatic | 9dpa | 48.22839914 | 46.29129432 | 47.25984673 | -0.061030289 |
| homeostatic | 9dpa | 124.6304832 | 142.4578511 | 133.5441671 | 0.193106161 |
| homeostatic | 9dpa | 89.39940123 | 97.70287079 | 93.55113601 | 0.128776588 |
| homeostatic | 9dpa | 27.89703311 | 27.20800698 | 27.55252005 | -0.041132363 |
| homeostatic | 9dpa | 242.9660416 | 247.7392588 | 245.3526502 | 0.02479028 |

| | | | | | |
|---|---|---|---|---|---|
| homeostatic | 9dpa | 2395.315553 | 2371.083983 | 2383.199768 | -0.014640151 |
| homeostatic | 9dpa | 37.71867111 | 39.66333316 | 38.69100214 | 0.083137506 |
| homeostatic | 9dpa | 79.03550979 | 90.93904926 | 84.98727953 | 0.203805461 |
| homeostatic | 9dpa | 794.1857932 | 779.2859701 | 786.7358816 | -0.028477734 |
| homeostatic | 9dpa | 70.26271528 | 68.93625967 | 69.59948748 | -0.028926405 |
| homeostatic | 9dpa | 46.27929628 | 57.98010234 | 52.12969931 | 0.326114868 |
| homeostatic | 9dpa | 295.5549717 | 291.0525162 | 293.303744 | -0.017248804 |
| homeostatic | 9dpa | 80.14701078 | 83.83621274 | 81.99161176 | 0.061973935 |
| homeostatic | 9dpa | 19.22751222 | 25.19552152 | 22.21151687 | 0.389748422 |
| homeostatic | 9dpa | 122.2463917 | 106.4787962 | 114.3625939 | -0.19970397 |
| homeostatic | 9dpa | 2055.253421 | 2083.944224 | 2069.598823 | 0.020930533 |
| homeostatic | 9dpa | 47.81830133 | 45.0293992 | 46.42385026 | -0.087715078 |
| homeostatic | 9dpa | 22.97255508 | 21.05184933 | 22.01220221 | -0.129256903 |
| homeostatic | 9dpa | 124.834824 | 119.2988766 | 122.0668503 | -0.06856295 |
| homeostatic | 9dpa | 30.2297649 | 31.68705421 | 30.95840956 | 0.075896291 |
| homeostatic | 9dpa | 38.1279062 | 34.71600369 | 36.42195495 | -0.131438824 |
| homeostatic | 9dpa | 48.93882365 | 53.59310945 | 51.26596655 | 0.132092975 |
| homeostatic | 9dpa | 210.5676221 | 203.0491969 | 206.8084095 | -0.05139115 |
| homeostatic | 9dpa | 100.653328 | 94.56864938 | 97.61098871 | -0.089271995 |
| homeostatic | 9dpa | 25.70984762 | 20.53356462 | 23.12170612 | -0.326528254 |
| homeostatic | 9dpa | 130.5977397 | 114.421199 | 122.5094693 | -0.190445261 |
| homeostatic | 9dpa | 45.4531925 | 43.47520986 | 44.46420118 | -0.057518368 |
| homeostatic | 9dpa | 113.2862985 | 118.2833273 | 115.7848129 | 0.059324473 |
| homeostatic | 9dpa | 116.52047 | 120.1255491 | 118.3230095 | 0.043147304 |
| homeostatic | 9dpa | 140.225931 | 150.8025488 | 145.5142399 | 0.103241229 |
| homeostatic | 9dpa | 75.35881487 | 67.83898133 | 71.5988981 | -0.15264945 |
| homeostatic | 9dpa | 145.4023017 | 136.1936579 | 140.7979798 | -0.096588616 |
| homeostatic | 9dpa | 76.47550781 | 72.97367871 | 74.72459326 | -0.065823571 |
| homeostatic | 9dpa | 77.37627722 | 101.1385195 | 89.25739834 | 0.38651789 |
| homeostatic | 9dpa | 131.3133825 | 134.7845289 | 133.0489557 | 0.035675521 |
| homeostatic | 9dpa | 68.16235776 | 52.12815775 | 60.14525776 | -0.38627638 |
| homeostatic | 9dpa | 22.67053076 | 19.88694153 | 21.27873614 | -0.188640288 |
| homeostatic | 9dpa | 51.21885009 | 53.05948959 | 52.13916984 | 0.054605516 |
| homeostatic | 9dpa | 61.75678699 | 60.00646169 | 60.88162434 | -0.03770805 |
| homeostatic | 9dpa | 153.6249338 | 121.1360055 | 137.3804696 | -0.342997466 |
| homeostatic | 9dpa | 133.1425385 | 152.4893747 | 142.8159566 | 0.196052425 |
| homeostatic | 9dpa | 420.5997522 | 416.1971618 | 418.398457 | -0.018264146 |
| homeostatic | 9dpa | 28.32160584 | 21.68131083 | 25.00145833 | -0.386013607 |
| homeostatic | 9dpa | 14.44014083 | 15.55306888 | 14.99660485 | 0.124480019 |
| homeostatic | 9dpa | 25.49955809 | 28.07959176 | 26.78957492 | 0.134132982 |
| homeostatic | 9dpa | 19.16824813 | 22.90899353 | 21.03862083 | 0.254255165 |
| homeostatic | 9dpa | 38.33731788 | 48.19325557 | 43.26528673 | 0.329797796 |
| homeostatic | 9dpa | 47.908401 | 48.58758612 | 48.24799356 | 0.030380329 |
| homeostatic | 9dpa | 238.5380529 | 236.1128804 | 237.3254666 | -0.018100268 |
| homeostatic | 9dpa | 130.6554576 | 136.4717303 | 133.563594 | 0.060085795 |

| | | | | | |
|---|---|---|---|---|---|
| homeostatic | 9dpa | 3064.526701 | 3119.91464 | 3092.220671 | 0.026090269 |
| homeostatic | 9dpa | 237.6603957 | 245.7329611 | 241.6966784 | 0.04977481 |
| homeostatic | 9dpa | 62.52491591 | 71.61486891 | 67.06989241 | 0.194735399 |
| homeostatic | 9dpa | 36.84913127 | 37.95822687 | 37.40367907 | 0.048089852 |
| homeostatic | 9dpa | 142.4794678 | 138.1955538 | 140.3375108 | -0.03943126 |
| homeostatic | 9dpa | 39.47709003 | 37.47331758 | 38.47520381 | -0.064234321 |
| homeostatic | 9dpa | 47.74346028 | 52.61693756 | 50.18019892 | 0.141513976 |
| homeostatic | 9dpa | 62.63613479 | 66.97751651 | 64.80682565 | 0.09700652 |
| homeostatic | 9dpa | 75.24408037 | 74.37109784 | 74.8075891 | -0.028481044 |
| homeostatic | 9dpa | 679.2193331 | 672.5575627 | 675.8884479 | -0.013027373 |
| homeostatic | 9dpa | 4684.103159 | 4605.761613 | 4644.932386 | -0.023992496 |
| homeostatic | 9dpa | 260.9816079 | 263.0795481 | 262.030578 | 0.015453663 |
| homeostatic | 9dpa | 22.62404411 | 26.82388246 | 24.72396329 | 0.244662693 |
| homeostatic | 9dpa | 61.11413171 | 60.58684019 | 60.85048595 | -0.03020077 |
| homeostatic | 9dpa | 23.80683861 | 19.08932761 | 21.44808311 | -0.31747689 |
| homeostatic | 9dpa | 329.4375382 | 333.2444132 | 331.3409757 | 0.019652885 |
| homeostatic | 9dpa | 112.4964844 | 114.2061786 | 113.3513315 | 0.020023242 |
| homeostatic | 9dpa | 341.0550646 | 335.0912824 | 338.0731735 | -0.024918097 |
| homeostatic | 9dpa | 247.8864288 | 245.742664 | 246.8145464 | -0.01492115 |
| homeostatic | 9dpa | 37.66921776 | 32.92257107 | 35.29589442 | -0.190875071 |
| homeostatic | 9dpa | 29.97891082 | 28.75921047 | 29.36906065 | -0.0640445 |
| homeostatic | 9dpa | 78.08109346 | 73.71705814 | 75.8990758 | -0.087128461 |
| homeostatic | 9dpa | 22.81352382 | 17.49341317 | 20.15346849 | -0.382841616 |
| homeostatic | 9dpa | 225.187915 | 217.336593 | 221.262254 | -0.052079563 |
| homeostatic | 9dpa | 29.75623647 | 32.78034879 | 31.26829263 | 0.137480561 |
| homeostatic | 9dpa | 18.76034502 | 14.35912687 | 16.55973595 | -0.382923102 |
| homeostatic | 9dpa | 168.0524512 | 171.2818255 | 169.6671384 | 0.029602405 |
| homeostatic | 9dpa | 25.41198687 | 28.28646092 | 26.8492239 | 0.152305397 |
| homeostatic | 9dpa | 78.02307103 | 68.32557972 | 73.17432537 | -0.190703396 |
| homeostatic | 9dpa | 327.012274 | 321.0416915 | 324.0269827 | -0.023667356 |
| homeostatic | 9dpa | 560.5500203 | 550.5138244 | 555.5319224 | -0.027722629 |
| homeostatic | 9dpa | 23.85603321 | 29.64554619 | 26.7507897 | 0.314587557 |
| homeostatic | 9dpa | 150.7071253 | 156.8110615 | 153.7590934 | 0.057596492 |
| homeostatic | 9dpa | 62935.63901 | 64247.67236 | 63591.65568 | 0.02977225 |
| homeostatic | 9dpa | 426.9073212 | 411.9520165 | 419.4296688 | -0.051782662 |
| homeostatic | 9dpa | 33.43040865 | 30.73065674 | 32.08053269 | -0.123096212 |
| homeostatic | 9dpa | 16.66620282 | 14.64249205 | 15.65434743 | -0.184384262 |
| homeostatic | 9dpa | 35.85780654 | 32.30366988 | 34.08073821 | -0.14958695 |
| homeostatic | 9dpa | 66.4122407 | 51.03490075 | 58.72357072 | -0.380875987 |
| homeostatic | 9dpa | 96.31738781 | 92.64876729 | 94.48307755 | -0.051779006 |
| homeostatic | 9dpa | 48.28441641 | 38.73155438 | 43.5079854 | -0.318102192 |
| homeostatic | 9dpa | 24.1904656 | 25.14922688 | 24.66984624 | 0.058328199 |
| homeostatic | 9dpa | 76.72583689 | 91.58484164 | 84.15533926 | 0.255306166 |
| homeostatic | 9dpa | 153.1080347 | 148.7800169 | 150.9440258 | -0.036487424 |
| homeostatic | 9dpa | 187.5114023 | 198.4408739 | 192.9761381 | 0.081175788 |

| | | | | | |
|---|---|---|---|---|---|
| homeostatic | 9dpa | 55.50051201 | 53.81899953 | 54.65975577 | -0.050063069 |
| homeostatic | 9dpa | 217.1957469 | 221.170544 | 219.1831455 | 0.030191256 |
| homeostatic | 9dpa | 289.7588828 | 299.9519348 | 294.8554088 | 0.048531835 |
| homeostatic | 9dpa | 67.56707773 | 77.32449595 | 72.44578684 | 0.193279012 |
| homeostatic | 9dpa | 97.7925099 | 112.5983549 | 105.1954324 | 0.203140343 |
| homeostatic | 9dpa | 164.9100789 | 173.6013454 | 169.2557122 | 0.071867465 |
| homeostatic | 9dpa | 120.0195412 | 117.5622501 | 118.7908957 | -0.034853928 |
| homeostatic | 9dpa | 2164.528406 | 2190.506443 | 2177.517425 | 0.016710983 |
| homeostatic | 9dpa | 31.43814868 | 24.13724481 | 27.78769675 | -0.379796087 |
| homeostatic | 9dpa | 50.58007344 | 40.60944273 | 45.59475809 | -0.31710092 |
| homeostatic | 9dpa | 190.0113533 | 195.7441227 | 192.877738 | 0.042819937 |
| homeostatic | 9dpa | 23.09173753 | 30.03956492 | 26.56565122 | 0.37947607 |
| homeostatic | 9dpa | 115.694836 | 112.682066 | 114.188451 | -0.037299025 |
| homeostatic | 9dpa | 25.87387458 | 32.29331215 | 29.08359336 | 0.319615589 |
| homeostatic | 9dpa | 247.4780158 | 253.9420884 | 250.7100521 | 0.037806662 |
| homeostatic | 9dpa | 247.4780158 | 253.9420884 | 250.7100521 | 0.037806662 |
| homeostatic | 9dpa | 32.1021355 | 31.09204675 | 31.59709112 | -0.051764271 |
| homeostatic | 9dpa | 93.00766025 | 84.98010409 | 88.99388217 | -0.130723917 |
| homeostatic | 9dpa | 91.97391968 | 87.68003243 | 89.82697605 | -0.064193771 |
| homeostatic | 9dpa | 443.0633384 | 434.4731623 | 438.7682503 | -0.027944644 |
| homeostatic | 9dpa | 252.9412529 | 250.8673473 | 251.9043001 | -0.0159724 |
| homeostatic | 9dpa | 76.95217138 | 87.95439867 | 82.45328503 | 0.192625813 |
| homeostatic | 9dpa | 23.2767133 | 24.43361693 | 23.85516511 | 0.079957962 |
| homeostatic | 9dpa | 56.53757028 | 45.42026811 | 50.9789192 | -0.31605239 |
| homeostatic | 9dpa | 278.7169801 | 362.1021716 | 320.4095759 | 0.377474171 |
| homeostatic | 9dpa | 36.7093649 | 38.86048419 | 37.78492454 | 0.078569733 |
| homeostatic | 9dpa | 60.7898231 | 59.79206754 | 60.29094532 | -0.027354973 |
| homeostatic | 9dpa | 39.93614308 | 49.80087636 | 44.86850972 | 0.318303745 |
| homeostatic | 9dpa | 232.0484973 | 226.3835785 | 229.2160379 | -0.034982629 |
| homeostatic | 9dpa | 31.63677314 | 28.66788308 | 30.15232811 | -0.137969314 |
| homeostatic | 9dpa | 57.97357574 | 69.89037133 | 63.93197354 | 0.27021295 |
| homeostatic | 9dpa | 12985.73747 | 12832.84917 | 12909.29332 | -0.016955538 |
| homeostatic | 9dpa | 33.60712526 | 35.03496629 | 34.32104577 | 0.05617347 |
| homeostatic | 9dpa | 33.60712526 | 35.03496629 | 34.32104577 | 0.05617347 |
| homeostatic | 9dpa | 33.60712526 | 35.03496629 | 34.32104577 | 0.05617347 |
| homeostatic | 9dpa | 33.60712526 | 35.03496629 | 34.32104577 | 0.05617347 |
| homeostatic | 9dpa | 61.63329457 | 47.4622862 | 54.54779038 | -0.376946574 |
| homeostatic | 9dpa | 26.43030199 | 32.87673319 | 29.65351759 | 0.315512172 |
| homeostatic | 9dpa | 13.25139356 | 17.22832668 | 15.23986012 | 0.377636086 |
| homeostatic | 9dpa | 87.5423234 | 91.27290464 | 89.40761402 | 0.059500902 |
| homeostatic | 9dpa | 17.93930798 | 22.29901617 | 20.11916207 | 0.315362221 |
| homeostatic | 9dpa | 49.57937023 | 41.78443219 | 45.68190121 | -0.246522164 |
| homeostatic | 9dpa | 20.86298988 | 23.73706239 | 22.30002613 | 0.183118444 |
| homeostatic | 9dpa | 135.6370961 | 144.0928722 | 139.8649842 | 0.086263049 |
| homeostatic | 9dpa | 24.168874 | 25.56867734 | 24.86877567 | 0.079785478 |

| | | | | | |
|---|---|---|---|---|---|
| homeostatic | 9dpa | 146.0679833 | 147.8763885 | 146.9721859 | 0.015309947 |
| homeostatic | 9dpa | 127.7567269 | 131.2665509 | 129.5116389 | 0.042946282 |
| homeostatic | 9dpa | 33.47108169 | 39.61391679 | 36.54249924 | 0.24345984 |
| homeostatic | 9dpa | 48.98925287 | 51.39866956 | 50.19396121 | 0.070701241 |
| homeostatic | 9dpa | 27.3979688 | 30.00230468 | 28.70013674 | 0.129642531 |
| homeostatic | 9dpa | 46.11686878 | 37.1092784 | 41.61307359 | -0.312079691 |
| homeostatic | 9dpa | 36.07706171 | 34.74389491 | 35.41047831 | -0.050787933 |
| homeostatic | 9dpa | 133.6491858 | 129.3137059 | 131.4814458 | -0.05028737 |
| homeostatic | 9dpa | 162.5390894 | 160.535489 | 161.5372892 | -0.018651085 |
| homeostatic | 9dpa | 66.38941327 | 67.33327929 | 66.86134628 | 0.020685493 |
| homeostatic | 9dpa | 33.44560686 | 34.9327214 | 34.18916413 | 0.053983841 |
| homeostatic | 9dpa | 56.70631233 | 53.24393861 | 54.97512547 | -0.087459902 |
| homeostatic | 9dpa | 14.23867181 | 16.819776 | 15.5292239 | 0.240193555 |
| homeostatic | 9dpa | 246.5669391 | 232.9880783 | 239.7775087 | -0.079196685 |
| homeostatic | 9dpa | 36.63125207 | 43.56170021 | 40.09647614 | 0.249080632 |
| homeostatic | 9dpa | 76.27076602 | 74.54074684 | 75.40575643 | -0.029660365 |
| homeostatic | 9dpa | 75.91985475 | 79.16721839 | 77.54353657 | 0.060999818 |
| homeostatic | 9dpa | 1100.140448 | 1126.895636 | 1113.518042 | 0.034076783 |
| homeostatic | 9dpa | 52.36463016 | 53.48344525 | 52.92403771 | 0.03373428 |
| homeostatic | 9dpa | 139.5933015 | 141.2074153 | 140.4003584 | 0.01928609 |
| homeostatic | 9dpa | 17.01107747 | 19.37063929 | 18.19085838 | 0.183817314 |
| homeostatic | 9dpa | 47.12508902 | 48.30613341 | 47.71561122 | 0.045355228 |
| homeostatic | 9dpa | 130.7454798 | 137.2735358 | 134.0095078 | 0.066823845 |
| homeostatic | 9dpa | 54.55286406 | 50.11546967 | 52.33416686 | -0.124605449 |
| homeostatic | 9dpa | 28.38870786 | 23.97034248 | 26.17952517 | -0.246662619 |
| homeostatic | 9dpa | 11.69240608 | 14.67440753 | 13.18340681 | 0.32678531 |
| homeostatic | 9dpa | 36.52977436 | 37.15747874 | 36.84362655 | 0.033219495 |
| homeostatic | 9dpa | 137.4117651 | 139.1259246 | 138.2688449 | 0.014442501 |
| homeostatic | 9dpa | 67.7715486 | 69.0694351 | 68.42049185 | 0.02331664 |
| homeostatic | 9dpa | 85.29316539 | 87.35065311 | 86.32190925 | 0.029166394 |
| homeostatic | 9dpa | 24.16591371 | 22.15947286 | 23.16269328 | -0.123986685 |
| homeostatic | 9dpa | 533.6979219 | 526.647427 | 530.1726744 | -0.021417887 |
| homeostatic | 9dpa | 129.4247004 | 116.9439157 | 123.1843081 | -0.146470468 |
| homeostatic | 9dpa | 37.27829029 | 38.0029153 | 37.6406028 | 0.029546493 |
| homeostatic | 9dpa | 134.8682126 | 149.1129791 | 141.9905958 | 0.14496789 |
| homeostatic | 9dpa | 43.37046674 | 49.54358314 | 46.45702494 | 0.193782232 |
| homeostatic | 9dpa | 523.5765653 | 510.70102 | 517.1387927 | -0.03530935 |
| homeostatic | 9dpa | 108.9456085 | 99.33143838 | 104.1385235 | -0.132442158 |
| homeostatic | 9dpa | 108.9456085 | 99.33143838 | 104.1385235 | -0.132442158 |
| homeostatic | 9dpa | 48.46106599 | 47.41587122 | 47.9384686 | -0.029641248 |
| homeostatic | 9dpa | 91.96001158 | 89.02417978 | 90.49209568 | -0.042037639 |
| homeostatic | 9dpa | 23.08885359 | 20.31208948 | 21.70047154 | -0.181307234 |
| homeostatic | 9dpa | 158.5756702 | 148.9845834 | 153.7801268 | -0.091239112 |
| homeostatic | 9dpa | 51.23006446 | 56.50854776 | 53.86930611 | 0.137839048 |
| homeostatic | 9dpa | 24.35394457 | 28.80707713 | 26.58051085 | 0.243606365 |

| | | | | | |
|---|---|---|---|---|---|
| homeostatic | 9dpa | 25.08983994 | 19.36812462 | 22.22898228 | -0.371412064 |
| homeostatic | 9dpa | 354.2621192 | 348.3033748 | 351.282747 | -0.022756532 |
| homeostatic | 9dpa | 150.5356645 | 121.9563318 | 136.2459982 | -0.304045999 |
| homeostatic | 9dpa | 91.1319652 | 92.30087493 | 91.71642006 | 0.029315774 |
| homeostatic | 9dpa | 19.24445419 | 22.03832438 | 20.64138929 | 0.194896784 |
| homeostatic | 9dpa | 811.1610501 | 803.1445362 | 807.1527932 | -0.015585359 |
| homeostatic | 9dpa | 50.42274754 | 53.02976498 | 51.72625626 | 0.072154002 |
| homeostatic | 9dpa | 66.57597007 | 62.73898221 | 64.65747614 | -0.083829485 |
| homeostatic | 9dpa | 36.07865715 | 41.17583449 | 38.62724582 | 0.18976453 |
| homeostatic | 9dpa | 199.6628949 | 195.6041403 | 197.6335176 | -0.030305692 |
| homeostatic | 9dpa | 309.2735665 | 312.8281526 | 311.0508596 | 0.01386598 |
| homeostatic | 9dpa | 43.49326641 | 45.72263382 | 44.60795011 | 0.075684535 |
| homeostatic | 9dpa | 40.3458365 | 38.22599153 | 39.28591401 | -0.068154512 |
| homeostatic | 9dpa | 1160.223809 | 1179.287337 | 1169.755573 | 0.023174228 |
| homeostatic | 9dpa | 105.5102773 | 109.0371902 | 107.2737337 | 0.043288869 |
| homeostatic | 9dpa | 38.70238474 | 36.28960362 | 37.49599418 | -0.102477292 |
| homeostatic | 9dpa | 42.21501898 | 44.12983423 | 43.1724266 | 0.052508383 |
| homeostatic | 9dpa | 48.8508296 | 50.71580559 | 49.78331759 | 0.06219794 |
| homeostatic | 9dpa | 1469.475309 | 1422.996644 | 1446.235977 | -0.046867287 |
| homeostatic | 9dpa | 43.16721498 | 38.91755741 | 41.0423862 | -0.148859396 |
| homeostatic | 9dpa | 33.69053266 | 36.69302059 | 35.19177662 | 0.121757847 |
| homeostatic | 9dpa | 56.94386629 | 53.84327448 | 55.39357039 | -0.082767456 |
| homeostatic | 9dpa | 56.4831355 | 49.6008056 | 53.04197055 | -0.18665292 |
| homeostatic | 9dpa | 20.12872786 | 15.59193563 | 17.86033174 | -0.368948763 |
| homeostatic | 9dpa | 431.8802996 | 444.9461126 | 438.4132061 | 0.04301085 |
| homeostatic | 9dpa | 46.96111435 | 46.35525938 | 46.65818687 | -0.032419052 |
| homeostatic | 9dpa | 246.1087413 | 251.1069115 | 248.6078264 | 0.024754801 |
| homeostatic | 9dpa | 113.8980419 | 130.3956149 | 122.1468284 | 0.195084757 |
| homeostatic | 9dpa | 84.5774515 | 83.13622742 | 83.85683946 | -0.019604923 |
| homeostatic | 9dpa | 141.7789584 | 136.3956042 | 139.0872813 | -0.054074285 |
| homeostatic | 9dpa | 9070.04545 | 9397.8406 | 9233.943025 | 0.051182442 |
| homeostatic | 9dpa | 219.8001604 | 214.2243976 | 217.012279 | -0.038910189 |
| homeostatic | 9dpa | 84686.0568 | 83493.16441 | 84089.6106 | -0.020454901 |
| homeostatic | 9dpa | 63.74267961 | 65.88431627 | 64.81349794 | 0.053875009 |
| homeostatic | 9dpa | 50.12516567 | 43.5822693 | 46.85371748 | -0.201466438 |
| homeostatic | 9dpa | 19.5862381 | 24.24856617 | 21.91740214 | 0.308790654 |
| homeostatic | 9dpa | 25.48379469 | 24.23306046 | 24.85842757 | -0.075239552 |
| homeostatic | 9dpa | 35.07721824 | 27.19016623 | 31.13369223 | -0.367067732 |
| homeostatic | 9dpa | 156.441966 | 159.635361 | 158.0386635 | 0.026912699 |
| homeostatic | 9dpa | 18.16219004 | 20.61863657 | 19.3904133 | 0.18295409 |
| homeostatic | 9dpa | 18.16219004 | 20.61863657 | 19.3904133 | 0.18295409 |
| homeostatic | 9dpa | 18.16219004 | 20.61863657 | 19.3904133 | 0.18295409 |
| homeostatic | 9dpa | 282.2010717 | 287.8361026 | 285.0185872 | 0.027425847 |
| homeostatic | 9dpa | 22.32441831 | 27.70457766 | 25.01449798 | 0.309329076 |
| homeostatic | 9dpa | 36.32722544 | 29.43764919 | 32.88243732 | -0.303674542 |

| | | | | | |
|---|---|---|---|---|---|
| homeostatic | 9dpa | 189.9313295 | 195.5255252 | 192.7284273 | 0.041770354 |
| homeostatic | 9dpa | 28.96600875 | 31.02556874 | 29.99578874 | 0.088359268 |
| homeostatic | 9dpa | 137.9267576 | 135.5911278 | 136.7589427 | -0.024716722 |
| homeostatic | 9dpa | 35.68707508 | 37.43396879 | 36.56052194 | 0.062157491 |
| homeostatic | 9dpa | 70.89077195 | 72.84613123 | 71.86845159 | 0.040513111 |
| homeostatic | 9dpa | 26.53363259 | 24.3743759 | 25.45400424 | -0.121242091 |
| homeostatic | 9dpa | 49.34686792 | 43.64430549 | 46.49558671 | -0.17828436 |
| homeostatic | 9dpa | 24.1891986 | 22.04976748 | 23.11948304 | -0.13443271 |
| homeostatic | 9dpa | 25.20288703 | 21.39237344 | 23.29763024 | -0.234413678 |
| homeostatic | 9dpa | 33.06991289 | 35.20674291 | 34.1383279 | 0.09414218 |
| homeostatic | 9dpa | 67.06459982 | 66.05091707 | 66.55775844 | -0.021963875 |
| homeostatic | 9dpa | 639.6060219 | 658.1957511 | 648.9008865 | 0.041862207 |
| homeostatic | 9dpa | 17.74939692 | 13.78829774 | 15.76884733 | -0.365817503 |
| homeostatic | 9dpa | 11.95223732 | 15.39118039 | 13.67170886 | 0.365979575 |
| homeostatic | 9dpa | 16383.24827 | 16193.22789 | 16288.23808 | -0.016744364 |
| homeostatic | 9dpa | 39.51799227 | 38.333093 | 38.92554263 | -0.053757058 |
| homeostatic | 9dpa | 143.9088932 | 139.3735119 | 141.6412025 | -0.04697618 |
| homeostatic | 9dpa | 37.60384006 | 34.48576262 | 36.04480134 | -0.120074319 |
| homeostatic | 9dpa | 53.98367468 | 52.42266991 | 53.2031723 | -0.041297455 |
| homeostatic | 9dpa | 14129.334 | 14011.22683 | 14070.28041 | -0.012083854 |
| homeostatic | 9dpa | 343.2973173 | 351.6057813 | 347.4515493 | 0.032596541 |
| homeostatic | 9dpa | 18.26543316 | 23.54689265 | 20.90616291 | 0.364275494 |
| homeostatic | 9dpa | 40.19654733 | 43.73388734 | 41.96521734 | 0.123269285 |
| homeostatic | 9dpa | 101.7332383 | 95.41152672 | 98.57238253 | -0.091692038 |
| homeostatic | 9dpa | 67.58671995 | 64.05883862 | 65.82277929 | -0.080418147 |
| homeostatic | 9dpa | 93.69509948 | 85.47135371 | 89.58322659 | -0.13173433 |
| homeostatic | 9dpa | 14.74532637 | 11.44081595 | 13.09307116 | -0.364204066 |
| homeostatic | 9dpa | 71.54800221 | 92.02221136 | 81.78510678 | 0.363004531 |
| homeostatic | 9dpa | 202.3227674 | 206.1463111 | 204.2345392 | 0.030567875 |
| homeostatic | 9dpa | 71.98092136 | 78.81793765 | 75.39942951 | 0.12958804 |
| homeostatic | 9dpa | 25.97376643 | 30.4599256 | 28.21684602 | 0.231964626 |
| homeostatic | 9dpa | 343.1610321 | 348.5503634 | 345.8556978 | 0.02177784 |
| homeostatic | 9dpa | 49.08780378 | 60.8140434 | 54.95092359 | 0.308094252 |
| homeostatic | 9dpa | 2281.363269 | 2219.394051 | 2250.37866 | -0.040067859 |
| homeostatic | 9dpa | 41.43449574 | 48.99015235 | 45.21232405 | 0.243008173 |
| homeostatic | 9dpa | 116.7460629 | 111.9860311 | 114.366047 | -0.062641076 |
| homeostatic | 9dpa | 37.37868511 | 32.97955746 | 35.17912128 | -0.178793075 |
| homeostatic | 9dpa | 47.25587848 | 38.29071654 | 42.77329751 | -0.303884412 |
| homeostatic | 9dpa | 18.240261 | 20.70937299 | 19.47481699 | 0.182039047 |
| homeostatic | 9dpa | 21.37321012 | 17.25976445 | 19.31648728 | -0.305402204 |
| homeostatic | 9dpa | 117.9875009 | 112.6326587 | 115.3100798 | -0.063952965 |
| homeostatic | 9dpa | 43.99995075 | 49.87665996 | 46.93830536 | 0.18075103 |
| homeostatic | 9dpa | 1175.721878 | 1183.059055 | 1179.390466 | 0.009372013 |
| homeostatic | 9dpa | 147.4901952 | 156.3919296 | 151.9410624 | 0.083804956 |
| homeostatic | 9dpa | 76.06651569 | 77.7981982 | 76.93235694 | 0.020424151 |

| | | | | | |
|---|---|---|---|---|---|
| homeostatic | 9dpa | 17.90029408 | 19.34871009 | 18.62450208 | 0.116056778 |
| homeostatic | 9dpa | 23.09916799 | 18.72697755 | 20.91307277 | -0.301134826 |
| homeostatic | 9dpa | 1478.863088 | 1497.727005 | 1488.295046 | 0.017732702 |
| homeostatic | 9dpa | 231.5411038 | 224.1473391 | 227.8442215 | -0.045637924 |
| homeostatic | 9dpa | 20.87098153 | 16.24377709 | 18.55737931 | -0.361788972 |
| homeostatic | 9dpa | 13.65791593 | 17.53149211 | 15.59470402 | 0.361962419 |
| homeostatic | 9dpa | 26.0857808 | 26.55626972 | 26.32102526 | 0.036868575 |
| homeostatic | 9dpa | 117.4244357 | 113.5850057 | 115.5047207 | -0.046944087 |
| homeostatic | 9dpa | 23.38752712 | 27.56137776 | 25.47445244 | 0.238691636 |
| homeostatic | 9dpa | 100.5905409 | 101.9886032 | 101.289572 | 0.027145514 |
| homeostatic | 9dpa | 21.08563887 | 18.70367385 | 19.89465636 | -0.177390445 |
| homeostatic | 9dpa | 72.83959175 | 70.81541692 | 71.82750434 | -0.041530564 |
| homeostatic | 9dpa | 94.7740182 | 90.05750123 | 92.41575971 | -0.069937951 |
| homeostatic | 9dpa | 191.4563122 | 198.366978 | 194.9116451 | 0.050195967 |
| homeostatic | 9dpa | 72.70847928 | 70.07114598 | 71.38981263 | -0.058357707 |
| homeostatic | 9dpa | 27.23875673 | 25.93447805 | 26.58661739 | -0.077071116 |
| homeostatic | 9dpa | 34.43916351 | 35.96205826 | 35.20061088 | 0.063282341 |
| homeostatic | 9dpa | 37.10556911 | 38.17767747 | 37.64162329 | 0.044581563 |
| homeostatic | 9dpa | 55647.30911 | 56398.99645 | 56023.15278 | 0.019359242 |
| homeostatic | 9dpa | 38.9022018 | 45.76971324 | 42.33595752 | 0.234501462 |
| homeostatic | 9dpa | 96.13921131 | 105.0170844 | 100.5781479 | 0.127105543 |
| homeostatic | 9dpa | 68.5173011 | 80.86017619 | 74.68873864 | 0.239196802 |
| homeostatic | 9dpa | 11.69240608 | 14.52822816 | 13.11031712 | 0.313493581 |
| homeostatic | 9dpa | 37.75673452 | 33.1865752 | 35.47165486 | -0.185168048 |
| homeostatic | 9dpa | 37.75673452 | 33.1865752 | 35.47165486 | -0.185168048 |
| homeostatic | 9dpa | 27.88933318 | 22.71819998 | 25.30376658 | -0.295187584 |
| homeostatic | 9dpa | 39.78797354 | 45.00403945 | 42.39600649 | 0.179196559 |
| homeostatic | 9dpa | 512.4320485 | 499.161264 | 505.7966563 | -0.037315001 |
| homeostatic | 9dpa | 70.98620692 | 57.8002834 | 64.39324516 | -0.296434831 |
| homeostatic | 9dpa | 29.67458694 | 25.31332125 | 27.49395409 | -0.22837763 |
| homeostatic | 9dpa | 47.44297606 | 45.64067327 | 46.54182467 | -0.064766227 |
| homeostatic | 9dpa | 115.759238 | 113.5853419 | 114.67229 | -0.032733294 |
| homeostatic | 9dpa | 88.00000449 | 93.11103728 | 90.55552089 | 0.077421302 |
| homeostatic | 9dpa | 83.33089512 | 70.84432727 | 77.08761119 | -0.233897425 |
| homeostatic | 9dpa | 160.5799598 | 153.2197288 | 156.8998443 | -0.066025163 |
| homeostatic | 9dpa | 31.93817442 | 25.98288519 | 28.9605298 | -0.296566981 |
| homeostatic | 9dpa | 87.18823898 | 89.522756 | 88.35549749 | 0.037438563 |
| homeostatic | 9dpa | 36.22285873 | 39.42972578 | 37.82629225 | 0.119003012 |
| homeostatic | 9dpa | 77.2077312 | 77.83965509 | 77.52369314 | 0.022027299 |
| homeostatic | 9dpa | 21.42203199 | 19.76412188 | 20.59307694 | -0.116399631 |
| homeostatic | 9dpa | 4949.480275 | 5045.626911 | 4997.553593 | 0.027697082 |
| homeostatic | 9dpa | 22.10769143 | 24.4684447 | 23.28806807 | 0.13914345 |
| homeostatic | 9dpa | 216.347295 | 236.9206242 | 226.6339596 | 0.131005142 |
| homeostatic | 9dpa | 40.85329078 | 39.76191636 | 40.30760357 | -0.039342148 |
| homeostatic | 9dpa | 16.39230152 | 13.25340763 | 14.82285458 | -0.308877728 |

| | | | | | |
|---|---|---|---|---|---|
| homeostatic | 9dpa | 82.36339767 | 83.84814583 | 83.10577175 | 0.018761671 |
| homeostatic | 9dpa | 192.5261248 | 188.1699005 | 190.3480126 | -0.036010988 |
| homeostatic | 9dpa | 15.30175378 | 19.59415558 | 17.44795468 | 0.357149219 |
| homeostatic | 9dpa | 316.7295427 | 325.8820266 | 321.3057846 | 0.039034284 |
| homeostatic | 9dpa | 16.26090982 | 20.09022766 | 18.17556874 | 0.304150353 |
| homeostatic | 9dpa | 39.53943527 | 39.96260269 | 39.75101898 | 0.028984451 |
| homeostatic | 9dpa | 18.86137478 | 23.26075029 | 21.06106253 | 0.302502447 |
| homeostatic | 9dpa | 23.99723377 | 25.15409504 | 24.57566441 | 0.062414218 |
| homeostatic | 9dpa | 22.76779616 | 18.47431217 | 20.62105416 | -0.300621914 |
| homeostatic | 9dpa | 23.4014042 | 22.35777256 | 22.87958838 | -0.078136049 |
| homeostatic | 9dpa | 207.4400362 | 201.221767 | 204.3309016 | -0.040779171 |
| homeostatic | 9dpa | 174.9283642 | 171.4706716 | 173.1995179 | -0.026619959 |
| homeostatic | 9dpa | 31.83279346 | 39.04592917 | 35.43936131 | 0.294815732 |
| homeostatic | 9dpa | 322.4469022 | 337.4152101 | 329.9310561 | 0.065203781 |
| homeostatic | 9dpa | 39.9924377 | 37.76149943 | 38.87696857 | -0.075968964 |
| homeostatic | 9dpa | 83.39446114 | 84.81498664 | 84.10472389 | 0.025332232 |
| homeostatic | 9dpa | 290.2095768 | 281.5152959 | 285.8624364 | -0.042005001 |
| homeostatic | 9dpa | 490.2847488 | 484.7758748 | 487.5303118 | -0.012929635 |
| homeostatic | 9dpa | 110.5209913 | 106.7430206 | 108.6320059 | -0.048699874 |
| homeostatic | 9dpa | 108.4689023 | 111.1534343 | 109.8111683 | 0.026430109 |
| homeostatic | 9dpa | 172.6668511 | 169.4302388 | 171.048545 | -0.021796211 |
| homeostatic | 9dpa | 29.28703558 | 28.26916836 | 28.77810197 | -0.062529591 |
| homeostatic | 9dpa | 38.3830044 | 37.66452134 | 38.02376287 | -0.033974029 |
| homeostatic | 9dpa | 68.01827801 | 69.75907221 | 68.88867511 | 0.044940235 |
| homeostatic | 9dpa | 53.22348675 | 55.48378963 | 54.35363819 | 0.064105799 |
| homeostatic | 9dpa | 12.21478354 | 9.517095717 | 10.86593963 | -0.355376312 |
| homeostatic | 9dpa | 32.71930259 | 28.87759282 | 30.7984477 | -0.179457805 |
| homeostatic | 9dpa | 37.70126557 | 41.42810432 | 39.56468494 | 0.135420109 |
| homeostatic | 9dpa | 1068.144487 | 1080.921721 | 1074.533104 | 0.018098164 |
| homeostatic | 9dpa | 106.3170693 | 115.6021191 | 110.9595942 | 0.120641336 |
| homeostatic | 9dpa | 22.77922807 | 18.54032383 | 20.65977595 | -0.297312477 |
| homeostatic | 9dpa | 286.6685882 | 276.7653611 | 281.7169747 | -0.05260946 |
| homeostatic | 9dpa | 29.61285562 | 32.31840824 | 30.96563193 | 0.120339151 |
| homeostatic | 9dpa | 31.54669056 | 28.7570619 | 30.15187623 | -0.131397135 |
| homeostatic | 9dpa | 3793.511126 | 3770.957955 | 3782.23454 | -0.008347027 |
| homeostatic | 9dpa | 48.62495088 | 38.07135256 | 43.34815172 | -0.353095836 |
| homeostatic | 9dpa | 211.3620314 | 209.7347892 | 210.5484103 | -0.01792115 |
| homeostatic | 9dpa | 36.27015035 | 32.19657242 | 34.23336138 | -0.170167459 |
| homeostatic | 9dpa | 266.9309104 | 261.131203 | 264.0310567 | -0.03202153 |
| homeostatic | 9dpa | 22.18764284 | 24.34554739 | 23.26659512 | 0.129461405 |
| homeostatic | 9dpa | 84.91709957 | 77.94903804 | 81.43306881 | -0.123070708 |
| homeostatic | 9dpa | 30.63243555 | 33.74619995 | 32.18931775 | 0.139062704 |
| homeostatic | 9dpa | 332.7703305 | 335.2542073 | 334.0122689 | 0.014626821 |
| homeostatic | 9dpa | 325.4050971 | 360.6843133 | 343.0447052 | 0.148381779 |
| homeostatic | 9dpa | 20.50239192 | 22.32867599 | 21.41553395 | 0.12446933 |

| | | | | | |
|---|---|---|---|---|---|
| homeostatic | 9dpa | 70.10512892 | 79.45269715 | 74.77891303 | 0.180760058 |
| homeostatic | 9dpa | 155.2921848 | 159.8640141 | 157.5780995 | 0.042808712 |
| homeostatic | 9dpa | 33.99617469 | 39.93935983 | 36.96776726 | 0.232087975 |
| homeostatic | 9dpa | 23.67258288 | 21.02534391 | 22.34896339 | -0.168150603 |
| homeostatic | 9dpa | 676.2836006 | 683.0691367 | 679.6763687 | 0.017088357 |
| homeostatic | 9dpa | 424.3419814 | 426.5682091 | 425.4550953 | 0.00948658 |
| homeostatic | 9dpa | 130.1150139 | 102.1063816 | 116.1106978 | -0.349976184 |
| homeostatic | 9dpa | 25.36282071 | 22.46712427 | 23.91497249 | -0.174592904 |
| homeostatic | 9dpa | 72.17419916 | 70.01033686 | 71.09226801 | -0.040611068 |
| homeostatic | 9dpa | 117.7153949 | 119.8707546 | 118.7930748 | 0.024323501 |
| homeostatic | 9dpa | 2292.102167 | 2274.471377 | 2283.286772 | -0.01102624 |
| homeostatic | 9dpa | 42.1683457 | 51.64406557 | 46.90620563 | 0.291827992 |
| homeostatic | 9dpa | 102.0093253 | 104.6973372 | 103.3533313 | 0.032694865 |
| homeostatic | 9dpa | 170.0001787 | 167.0919127 | 168.5460457 | -0.030287131 |
| homeostatic | 9dpa | 37.49553496 | 29.38612011 | 33.44082754 | -0.349895701 |
| homeostatic | 9dpa | 1329.336818 | 1322.370105 | 1325.853461 | -0.007293697 |
| homeostatic | 9dpa | 599.8309097 | 606.2495842 | 603.0402469 | 0.014743647 |
| homeostatic | 9dpa | 81.56184248 | 77.16401298 | 79.36292773 | -0.082770233 |
| homeostatic | 9dpa | 53.24807679 | 56.07112132 | 54.65959906 | 0.07051447 |
| homeostatic | 9dpa | 188.1536644 | 183.4679626 | 185.8108135 | -0.03838216 |
| homeostatic | 9dpa | 179.6230738 | 174.8550772 | 177.2390755 | -0.037267449 |
| homeostatic | 9dpa | 532.2267981 | 537.7517308 | 534.9892645 | 0.017997528 |
| homeostatic | 9dpa | 17.3510693 | 19.67266929 | 18.51186929 | 0.179233373 |
| homeostatic | 9dpa | 36.89353 | 39.30147129 | 38.09750064 | 0.084835741 |
| homeostatic | 9dpa | 83.30198219 | 76.48131804 | 79.89165012 | -0.124981949 |
| homeostatic | 9dpa | 250.1979426 | 256.1079898 | 253.1529662 | 0.030574422 |
| homeostatic | 9dpa | 235.3775912 | 238.0026797 | 236.6901354 | 0.014994542 |
| homeostatic | 9dpa | 28.32648803 | 33.32603531 | 30.82626167 | 0.232983957 |
| homeostatic | 9dpa | 119.0403818 | 129.0605266 | 124.0504542 | 0.11653842 |
| homeostatic | 9dpa | 31.8348825 | 35.8156769 | 33.8252797 | 0.170120062 |
| homeostatic | 9dpa | 21.19692244 | 16.65385278 | 18.92538761 | -0.349239873 |
| homeostatic | 9dpa | 85.57412562 | 89.22700208 | 87.40056385 | 0.059403198 |
| homeostatic | 9dpa | 116.6265457 | 103.1415721 | 109.8840589 | -0.177210687 |
| homeostatic | 9dpa | 23.45137751 | 24.07430107 | 23.76283929 | 0.040081837 |
| homeostatic | 9dpa | 322.5399954 | 324.4216789 | 323.4808371 | 0.014022 |
| homeostatic | 9dpa | 30.04708015 | 36.70899454 | 33.37803735 | 0.289493151 |
| homeostatic | 9dpa | 37.22708961 | 36.96459846 | 37.09584403 | -0.032732087 |
| homeostatic | 9dpa | 257.5090346 | 236.7451078 | 247.1270712 | -0.120961208 |
| homeostatic | 9dpa | 19.403854 | 15.75532394 | 17.57958897 | -0.298297883 |
| homeostatic | 9dpa | 30.13048908 | 30.95461041 | 30.54254975 | 0.049226594 |
| homeostatic | 9dpa | 69.83618652 | 61.44260379 | 65.63939515 | -0.182948462 |
| homeostatic | 9dpa | 51.14223586 | 50.3223619 | 50.73229888 | -0.028738913 |
| homeostatic | 9dpa | 198.1501661 | 199.7247801 | 198.9374731 | 0.015787507 |
| homeostatic | 9dpa | 46.1157389 | 39.38862179 | 42.75218035 | -0.229174155 |
| homeostatic | 9dpa | 162.119198 | 132.7938835 | 147.4565407 | -0.288071504 |

| | | | | | |
|---|---|---|---|---|---|
| homeostatic | 9dpa | 90.68110492 | 71.31889925 | 81.00000209 | -0.346384683 |
| homeostatic | 9dpa | 1074.153607 | 1088.767494 | 1081.460551 | 0.0197764 |
| homeostatic | 9dpa | 115.0197841 | 111.6065418 | 113.3131629 | -0.046797757 |
| homeostatic | 9dpa | 266.7080392 | 264.4195218 | 265.5637805 | -0.013832289 |
| homeostatic | 9dpa | 32.49561427 | 33.29077525 | 32.89319476 | 0.04323311 |
| homeostatic | 9dpa | 34.37192196 | 29.41018473 | 31.89105335 | -0.226947541 |
| homeostatic | 9dpa | 39.22944839 | 38.19403716 | 38.71174277 | -0.048145025 |
| homeostatic | 9dpa | 71.02987671 | 72.28260343 | 71.65624007 | 0.021472032 |
| homeostatic | 9dpa | 22.73975737 | 25.46693292 | 24.10334515 | 0.163551398 |
| homeostatic | 9dpa | 125.1995265 | 118.2279248 | 121.7137257 | -0.086049708 |
| homeostatic | 9dpa | 55.78434426 | 57.26322259 | 56.52378343 | 0.044172192 |
| homeostatic | 9dpa | 181.9043075 | 180.2824069 | 181.0933572 | -0.014326986 |
| homeostatic | 9dpa | 67.04051909 | 69.70057413 | 68.37054661 | 0.055763632 |
| homeostatic | 9dpa | 55.82680762 | 57.60762046 | 56.71721404 | 0.043370145 |
| homeostatic | 9dpa | 309.4218811 | 313.479189 | 311.450535 | 0.020215299 |
| homeostatic | 9dpa | 379.9377434 | 373.943163 | 376.9404532 | -0.022252047 |
| homeostatic | 9dpa | 19.60438395 | 16.03410501 | 17.81924448 | -0.291843427 |
| homeostatic | 9dpa | 60.80798585 | 67.00344574 | 63.9057158 | 0.138305876 |
| homeostatic | 9dpa | 9820.92009 | 9871.724031 | 9846.322061 | 0.007342236 |
| homeostatic | 9dpa | 434.2796495 | 454.3793849 | 444.3295172 | 0.064784676 |
| homeostatic | 9dpa | 36.10282913 | 37.27850743 | 36.69066828 | 0.052155964 |
| homeostatic | 9dpa | 62.3124195 | 64.24939693 | 63.28090821 | 0.043440632 |
| homeostatic | 9dpa | 190.2755526 | 187.3695347 | 188.8225437 | -0.020885127 |
| homeostatic | 9dpa | 29.61418278 | 30.22246539 | 29.91832409 | 0.03537317 |
| homeostatic | 9dpa | 146.022152 | 142.6652045 | 144.3436783 | -0.034247876 |
| homeostatic | 9dpa | 32.03849925 | 26.18332229 | 29.11091077 | -0.291576969 |
| homeostatic | 9dpa | 90.91610979 | 98.42073269 | 94.66842124 | 0.115821309 |
| homeostatic | 9dpa | 125.6231651 | 121.2292354 | 123.4262002 | -0.051141214 |
| homeostatic | 9dpa | 141.2324209 | 153.2558515 | 147.2441362 | 0.117612645 |
| homeostatic | 9dpa | 120.565873 | 130.5738257 | 125.5698494 | 0.115016095 |
| homeostatic | 9dpa | 24.55306964 | 29.89709531 | 27.22508247 | 0.284349085 |
| homeostatic | 9dpa | 590.0036079 | 584.1822838 | 587.0929458 | -0.014972447 |
| homeostatic | 9dpa | 198.246269 | 204.3512943 | 201.2987816 | 0.04286151 |
| homeostatic | 9dpa | 142.3215292 | 134.0702512 | 138.1958902 | -0.08455943 |
| homeostatic | 9dpa | 22.13378494 | 20.71462577 | 21.42420536 | -0.091829125 |
| homeostatic | 9dpa | 103.2732729 | 101.2262161 | 102.2497445 | -0.027972566 |
| homeostatic | 9dpa | 115.1316794 | 102.2696187 | 108.7006491 | -0.170565893 |
| homeostatic | 9dpa | 89.36459359 | 91.94761788 | 90.65610574 | 0.03936242 |
| homeostatic | 9dpa | 100.4418442 | 97.20040853 | 98.82112634 | -0.050968881 |
| homeostatic | 9dpa | 28.32004372 | 33.01359251 | 30.66681811 | 0.221174483 |
| homeostatic | 9dpa | 524.9673559 | 527.5962229 | 526.2817894 | 0.008120092 |
| homeostatic | 9dpa | 176.9499574 | 168.2767319 | 172.6133447 | -0.07111745 |
| homeostatic | 9dpa | 17.60665731 | 21.57334664 | 19.59000198 | 0.291796901 |
| homeostatic | 9dpa | 60.63416834 | 57.93678621 | 59.28547727 | -0.06763925 |
| homeostatic | 9dpa | 159.1084079 | 183.3629597 | 171.2356838 | 0.204777424 |

| | | | | | |
|---|---|---|---|---|---|
| homeostatic | 9dpa | 72.49829813 | 75.10871336 | 73.80350575 | 0.046952953 |
| homeostatic | 9dpa | 36.32722544 | 44.19537037 | 40.26129791 | 0.283164377 |
| homeostatic | 9dpa | 84.15819436 | 80.90324305 | 82.5307187 | -0.060753928 |
| homeostatic | 9dpa | 15650.99821 | 15501.11212 | 15576.05517 | -0.013768823 |
| homeostatic | 9dpa | 43.28804084 | 35.61845634 | 39.45324859 | -0.281422318 |
| homeostatic | 9dpa | 27.61661045 | 27.18730378 | 27.40195712 | -0.03243374 |
| homeostatic | 9dpa | 23.4433324 | 20.06069128 | 21.75201184 | -0.224804801 |
| homeostatic | 9dpa | 25.4775436 | 28.57966686 | 27.02860523 | 0.164927993 |
| homeostatic | 9dpa | 19.59875574 | 15.98996808 | 17.79436191 | -0.293910127 |
| homeostatic | 9dpa | 21.8102183 | 17.9010312 | 19.85562475 | -0.287661286 |
| homeostatic | 9dpa | 33.65077814 | 36.49644561 | 35.07361188 | 0.117812031 |
| homeostatic | 9dpa | 124.9645592 | 122.7992889 | 123.881924 | -0.022717153 |
| homeostatic | 9dpa | 29.61876877 | 33.02309532 | 31.32093205 | 0.158009324 |
| homeostatic | 9dpa | 56.89199441 | 52.25116829 | 54.57158135 | -0.125059771 |
| homeostatic | 9dpa | 25.13614055 | 26.02895649 | 25.58254852 | 0.0556119 |
| homeostatic | 9dpa | 16.95635162 | 19.68836612 | 18.32235887 | 0.217052159 |
| homeostatic | 9dpa | 14.78541181 | 18.70025825 | 16.74283503 | 0.340464576 |
| homeostatic | 9dpa | 20.18821343 | 18.31149363 | 19.24985353 | -0.143023315 |
| homeostatic | 9dpa | 47.357863 | 37.4005165 | 42.37918975 | -0.339398246 |
| homeostatic | 9dpa | 36.50714884 | 33.19319401 | 34.85017142 | -0.133123016 |
| homeostatic | 9dpa | 21.77244402 | 23.07926632 | 22.42585517 | 0.088916239 |
| homeostatic | 9dpa | 16.889031 | 20.61506653 | 18.75204877 | 0.287817268 |
| homeostatic | 9dpa | 170.1155815 | 147.5722343 | 158.8439079 | -0.205185118 |
| homeostatic | 9dpa | 224.5144945 | 234.6416207 | 229.5780576 | 0.061311089 |
| homeostatic | 9dpa | 466.7231916 | 462.261343 | 464.4922673 | -0.012590689 |
| homeostatic | 9dpa | 40.16066268 | 42.61737409 | 41.38901838 | 0.083579013 |
| homeostatic | 9dpa | 40.36024931 | 43.71319219 | 42.03672075 | 0.114444756 |
| homeostatic | 9dpa | 23.34033618 | 27.23884332 | 25.28958975 | 0.222163248 |
| homeostatic | 9dpa | 93.46319603 | 82.81266932 | 88.13793268 | -0.175649722 |
| homeostatic | 9dpa | 108.5536022 | 96.27807377 | 102.415838 | -0.173597848 |
| homeostatic | 9dpa | 223.2971464 | 229.2278341 | 226.2624903 | 0.037197631 |
| homeostatic | 9dpa | 12.99156231 | 16.43030325 | 14.71093278 | 0.33943632 |
| homeostatic | 9dpa | 38.85909703 | 32.01333245 | 35.43621474 | -0.279328058 |
| homeostatic | 9dpa | 346.7204376 | 341.6182181 | 344.1693278 | -0.01904434 |
| homeostatic | 9dpa | 32.76761216 | 30.84356264 | 31.8055874 | -0.077229121 |
| homeostatic | 9dpa | 62.95661216 | 71.31142211 | 67.13401713 | 0.178415672 |
| homeostatic | 9dpa | 21.30616219 | 16.8377426 | 19.0719524 | -0.33896322 |
| homeostatic | 9dpa | 22.06536812 | 27.88342079 | 24.97439445 | 0.338684694 |
| homeostatic | 9dpa | 74.32506428 | 70.16952929 | 72.24729679 | -0.084546379 |
| homeostatic | 9dpa | 49.12982525 | 42.19435982 | 45.66209254 | -0.219551238 |
| homeostatic | 9dpa | 22.42704351 | 23.36436049 | 22.895702 | 0.055216037 |
| homeostatic | 9dpa | 74.07450174 | 72.98980529 | 73.53215352 | -0.019865008 |
| homeostatic | 9dpa | 157.7412543 | 166.849532 | 162.2953931 | 0.081135264 |
| homeostatic | 9dpa | 92.39386894 | 87.78291032 | 90.08838963 | -0.075862709 |
| homeostatic | 9dpa | 46.09243046 | 42.31316056 | 44.20279551 | -0.119584398 |

| | | | | | |
|---|---|---|---|---|---|
| homeostatic | 9dpa | 40.59721649 | 32.12883705 | 36.36302677 | -0.337178457 |
| homeostatic | 9dpa | 263.2546302 | 259.851148 | 261.5528891 | -0.016285399 |
| homeostatic | 9dpa | 161.7305829 | 164.5277382 | 163.1291606 | 0.021883059 |
| homeostatic | 9dpa | 25.28087681 | 20.80198096 | 23.04142888 | -0.281337208 |
| homeostatic | 9dpa | 113.5307185 | 119.3293248 | 116.4300217 | 0.068615326 |
| homeostatic | 9dpa | 21.40229941 | 26.14232876 | 23.77231409 | 0.287880449 |
| homeostatic | 9dpa | 18.25829546 | 19.55184047 | 18.90506797 | 0.088052262 |
| homeostatic | 9dpa | 84.82633646 | 81.46470859 | 83.14552253 | -0.06244027 |
| homeostatic | 9dpa | 25.20363088 | 19.95013846 | 22.57688467 | -0.336687635 |
| homeostatic | 9dpa | 29.96621804 | 32.29069736 | 31.1284577 | 0.107825696 |
| homeostatic | 9dpa | 82.03779328 | 91.95482824 | 86.99631076 | 0.165514326 |
| homeostatic | 9dpa | 150.3786602 | 174.7136036 | 162.5461319 | 0.215985493 |
| homeostatic | 9dpa | 84.43815434 | 82.57714781 | 83.50765107 | -0.023813621 |
| homeostatic | 9dpa | 69.05900858 | 59.24023974 | 64.14962416 | -0.222415594 |
| homeostatic | 9dpa | 505.3594227 | 516.8324532 | 511.095938 | 0.031716303 |
| homeostatic | 9dpa | 129.1197739 | 131.352347 | 130.2360604 | 0.026592151 |
| homeostatic | 9dpa | 30.89306169 | 37.46286154 | 34.17796162 | 0.278794919 |
| homeostatic | 9dpa | 59.06831003 | 52.72048823 | 55.89439913 | -0.163700555 |
| homeostatic | 9dpa | 115.9847284 | 124.2108518 | 120.0977901 | 0.097383628 |
| homeostatic | 9dpa | 193.5963185 | 199.4547665 | 196.5255425 | 0.042863819 |
| homeostatic | 9dpa | 44.13171896 | 43.04314772 | 43.58743334 | -0.042424719 |
| homeostatic | 9dpa | 28.18593683 | 31.48750757 | 29.8367222 | 0.159005571 |
| homeostatic | 9dpa | 41.15983086 | 39.35870832 | 40.25926959 | -0.069142155 |
| homeostatic | 9dpa | 445.5892983 | 439.4373781 | 442.5133382 | -0.017386708 |
| homeostatic | 9dpa | 40.69082053 | 39.11138091 | 39.90110072 | -0.049163963 |
| homeostatic | 9dpa | 34.81243335 | 28.62202143 | 31.71722739 | -0.28365892 |
| homeostatic | 9dpa | 371.8916053 | 376.2131887 | 374.052397 | 0.015722925 |
| homeostatic | 9dpa | 39.22729065 | 35.0827421 | 37.15501637 | -0.162222755 |
| homeostatic | 9dpa | 15.1199902 | 13.34151535 | 14.23075278 | -0.169550503 |
| homeostatic | 9dpa | 26.59677361 | 24.64928898 | 25.62303129 | -0.109602904 |
| homeostatic | 9dpa | 54.71292636 | 57.00754325 | 55.8602348 | 0.044895323 |
| homeostatic | 9dpa | 1313.803501 | 1321.061745 | 1317.432623 | 0.007516701 |
| homeostatic | 9dpa | 86.9778396 | 84.33064738 | 85.65424349 | -0.046287471 |
| homeostatic | 9dpa | 21.35474318 | 16.91339016 | 19.13406667 | -0.334107331 |
| homeostatic | 9dpa | 83.78781097 | 81.86548871 | 82.82664984 | -0.035952491 |
| homeostatic | 9dpa | 243.6316452 | 233.0366062 | 238.3341257 | -0.064471286 |
| homeostatic | 9dpa | 1403.573097 | 1432.189585 | 1417.881341 | 0.02896545 |
| homeostatic | 9dpa | 50.07846692 | 41.21430668 | 45.6463868 | -0.280651826 |
| homeostatic | 9dpa | 32.61247572 | 25.88851974 | 29.25049773 | -0.333615371 |
| homeostatic | 9dpa | 8.568968645 | 10.82410845 | 9.696538548 | 0.334715345 |
| homeostatic | 9dpa | 62.04939884 | 58.98900704 | 60.51920294 | -0.075948972 |
| homeostatic | 9dpa | 33.30550209 | 35.90399992 | 34.604751 | 0.108714655 |
| homeostatic | 9dpa | 25.61210618 | 26.96635076 | 26.28922847 | 0.064844921 |
| homeostatic | 9dpa | 342.2102114 | 336.6879582 | 339.4490848 | -0.017723075 |
| homeostatic | 9dpa | 64.44825966 | 63.06153026 | 63.75489496 | -0.021067717 |

| | | | | | |
|---|---|---|---|---|---|
| homeostatic | 9dpa | 63.72414662 | 61.49060386 | 62.60737524 | -0.052123485 |
| homeostatic | 9dpa | 127.7864733 | 143.5843962 | 135.6854347 | 0.168082582 |
| homeostatic | 9dpa | 401.6097303 | 407.2309532 | 404.4203417 | 0.021576891 |
| homeostatic | 9dpa | 36.89603696 | 44.79966749 | 40.84785222 | 0.279676384 |
| homeostatic | 9dpa | 103.252954 | 105.6766089 | 104.4647815 | 0.038357987 |
| homeostatic | 9dpa | 86.53491608 | 97.7654914 | 92.15020374 | 0.1757912 |
| homeostatic | 9dpa | 22.77834869 | 26.39649626 | 24.58742248 | 0.21364496 |
| homeostatic | 9dpa | 353.5724228 | 346.6360583 | 350.1042406 | -0.025901528 |
| homeostatic | 9dpa | 1608.321143 | 1633.097869 | 1620.709506 | 0.021674727 |
| homeostatic | 9dpa | 39.53750048 | 45.86120518 | 42.69935283 | 0.214945324 |
| homeostatic | 9dpa | 246.7165654 | 235.2914776 | 241.0040215 | -0.068855756 |
| homeostatic | 9dpa | 101.6076766 | 104.8911465 | 103.2494115 | 0.039766239 |
| homeostatic | 9dpa | 280.0189502 | 282.6069784 | 281.3129643 | 0.016987134 |
| homeostatic | 9dpa | 278.7595526 | 290.7025142 | 284.7310334 | 0.060852153 |
| homeostatic | 9dpa | 85.61661558 | 82.92982761 | 84.2732216 | -0.050755546 |
| homeostatic | 9dpa | 119.8791642 | 118.0336394 | 118.9564018 | -0.015433614 |
| homeostatic | 9dpa | 40.17880128 | 38.39660399 | 39.28770264 | -0.061722998 |
| homeostatic | 9dpa | 56.98114358 | 54.79953274 | 55.89033816 | -0.062607653 |
| homeostatic | 9dpa | 126.1072218 | 131.6242368 | 128.8657293 | 0.058210189 |
| homeostatic | 9dpa | 38.656278 | 37.54660552 | 38.10144176 | -0.0458622 |
| homeostatic | 9dpa | 95.04463353 | 92.57329843 | 93.80896598 | -0.040783425 |
| homeostatic | 9dpa | 70.49954176 | 74.85333154 | 72.67643665 | 0.08355124 |
| homeostatic | 9dpa | 320.1886756 | 330.8817213 | 325.5351984 | 0.048236514 |
| homeostatic | 9dpa | 35.41351436 | 41.16293505 | 38.2882247 | 0.21534985 |
| homeostatic | 9dpa | 213.5544764 | 231.7967362 | 222.6756063 | 0.118417822 |
| homeostatic | 9dpa | 41.41129227 | 33.00460647 | 37.20794937 | -0.328729332 |
| homeostatic | 9dpa | 13.54009439 | 16.39651461 | 14.9683045 | 0.277155427 |
| homeostatic | 9dpa | 21.700669 | 17.26734756 | 19.48400828 | -0.328985457 |
| homeostatic | 9dpa | 454.1224327 | 460.1976951 | 457.1600639 | 0.019613918 |
| homeostatic | 9dpa | 34.43691493 | 33.86909402 | 34.15300448 | -0.027226184 |
| homeostatic | 9dpa | 48.90574125 | 44.88018862 | 46.89296493 | -0.123191516 |
| homeostatic | 9dpa | 67.42038613 | 72.90490633 | 70.16264623 | 0.113720461 |
| homeostatic | 9dpa | 26.55063473 | 22.81575027 | 24.6831925 | -0.21890068 |
| homeostatic | 9dpa | 20.82641866 | 22.02141597 | 21.42391731 | 0.077365589 |
| homeostatic | 9dpa | 158.4336891 | 157.313767 | 157.8737281 | -0.015306865 |
| homeostatic | 9dpa | 106.0114368 | 126.7072601 | 116.3593485 | 0.257573263 |
| homeostatic | 9dpa | 50.27043084 | 56.16709594 | 53.21876339 | 0.160123367 |
| homeostatic | 9dpa | 52.65296392 | 51.34159916 | 51.99728154 | -0.02902564 |
| homeostatic | 9dpa | 24.00224653 | 24.71564507 | 24.3589458 | 0.046875237 |
| homeostatic | 9dpa | 205.6746781 | 207.3764714 | 206.5255748 | 0.015305622 |
| homeostatic | 9dpa | 140.9037397 | 146.6564799 | 143.7801098 | 0.056437118 |
| homeostatic | 9dpa | 50.89424888 | 46.73259461 | 48.81342174 | -0.122894623 |
| homeostatic | 9dpa | 25.99979438 | 21.47662431 | 23.73820934 | -0.274725929 |
| homeostatic | 9dpa | 34.05445709 | 36.69008877 | 35.37227293 | 0.107824252 |
| homeostatic | 9dpa | 33.40084589 | 35.47556695 | 34.43820642 | 0.085339155 |

| | | | | | |
|---|---|---|---|---|---|
| homeostatic | 9dpa | 113.0536214 | 108.3516188 | 110.7026201 | -0.063673357 |
| homeostatic | 9dpa | 121.0186586 | 119.6205723 | 120.3196155 | -0.019165004 |
| homeostatic | 9dpa | 2570.012353 | 2639.714479 | 2604.863416 | 0.038518626 |
| homeostatic | 9dpa | 77.50145109 | 75.5781131 | 76.53978209 | -0.043423093 |
| homeostatic | 9dpa | 52.65989433 | 53.2188919 | 52.93939312 | 0.024925712 |
| homeostatic | 9dpa | 3124.391192 | 3090.647318 | 3107.519255 | -0.015841201 |
| homeostatic | 9dpa | 87.26525484 | 83.90548548 | 85.58537016 | -0.060325976 |
| homeostatic | 9dpa | 87.26525484 | 83.90548548 | 85.58537016 | -0.060325976 |
| homeostatic | 9dpa | 87.26525484 | 83.90548548 | 85.58537016 | -0.060325976 |
| homeostatic | 9dpa | 87.26525484 | 83.90548548 | 85.58537016 | -0.060325976 |
| homeostatic | 9dpa | 19.22751222 | 15.32160676 | 17.27455949 | -0.326921919 |
| homeostatic | 9dpa | 126.5572542 | 124.6478624 | 125.6025583 | -0.014727229 |
| homeostatic | 9dpa | 90.01566115 | 91.25181769 | 90.63373942 | 0.021260304 |
| homeostatic | 9dpa | 82.53940853 | 83.13123987 | 82.8353242 | 0.022356405 |
| homeostatic | 9dpa | 56.92138024 | 55.36286774 | 56.14212399 | -0.041752776 |
| homeostatic | 9dpa | 70.54817784 | 69.20027508 | 69.87422646 | -0.028071693 |
| homeostatic | 9dpa | 104.8775793 | 108.9668009 | 106.9221901 | 0.055665045 |
| homeostatic | 9dpa | 52.76350641 | 50.78345824 | 51.77348233 | -0.047914157 |
| homeostatic | 9dpa | 21.16473233 | 17.4960059 | 19.33036911 | -0.27220799 |
| homeostatic | 9dpa | 56.99730524 | 58.76556825 | 57.88143674 | 0.043195477 |
| homeostatic | 9dpa | 12.99156231 | 16.27687344 | 14.63421788 | 0.325465207 |
| homeostatic | 9dpa | 17.22286837 | 21.53869031 | 19.38077934 | 0.325152617 |
| homeostatic | 9dpa | 134.8758566 | 137.4941193 | 136.1849879 | 0.020996868 |
| homeostatic | 9dpa | 573.2430789 | 566.9097131 | 570.076396 | -0.011760911 |
| homeostatic | 9dpa | 20.52042491 | 25.70040848 | 23.11041669 | 0.32449761 |
| homeostatic | 9dpa | 623.0900379 | 634.7615125 | 628.9257752 | 0.028231364 |
| homeostatic | 9dpa | 337.4378433 | 346.7824339 | 342.1101386 | 0.037073713 |
| homeostatic | 9dpa | 96.72224808 | 99.82912699 | 98.27568754 | 0.042066128 |
| homeostatic | 9dpa | 136.0881026 | 121.4349534 | 128.761528 | -0.165177804 |
| homeostatic | 9dpa | 34.30708734 | 29.68674973 | 31.99691854 | -0.208308041 |
| homeostatic | 9dpa | 76.76074019 | 78.00103916 | 77.38088968 | 0.016729092 |
| homeostatic | 9dpa | 17.05058467 | 15.16263932 | 16.10661199 | -0.175280733 |
| homeostatic | 9dpa | 99.74524503 | 97.23364221 | 98.48944362 | -0.029548533 |
| homeostatic | 9dpa | 313.4302778 | 325.6535236 | 319.5419007 | 0.056256911 |
| homeostatic | 9dpa | 102.193253 | 103.9333752 | 103.0633141 | 0.016204789 |
| homeostatic | 9dpa | 52.80807988 | 43.8100987 | 48.30908929 | -0.270427809 |
| homeostatic | 9dpa | 263.6779805 | 268.0007843 | 265.8393824 | 0.025039766 |
| homeostatic | 9dpa | 31.89994198 | 38.511788 | 35.20586499 | 0.271477019 |
| homeostatic | 9dpa | 371.7510963 | 369.2916667 | 370.5213815 | -0.013736526 |
| homeostatic | 9dpa | 31.62729415 | 32.16134066 | 31.89431741 | 0.034771354 |
| homeostatic | 9dpa | 6761.834089 | 6834.702842 | 6798.268466 | 0.01562098 |
| homeostatic | 9dpa | 146.4969595 | 149.4994565 | 147.998208 | 0.03109509 |
| homeostatic | 9dpa | 51.31742196 | 62.04860927 | 56.68301562 | 0.273370653 |
| homeostatic | 9dpa | 21.81876041 | 20.33589083 | 21.07732562 | -0.093244989 |
| homeostatic | 9dpa | 47.02399308 | 38.99138502 | 43.00768905 | -0.270381435 |

| | | | | | |
|---|---|---|---|---|---|
| homeostatic | 9dpa | 54.82834477 | 57.652744 | 56.24054438 | 0.074007408 |
| homeostatic | 9dpa | 20.88403343 | 24.16638116 | 22.5252073 | 0.208363461 |
| homeostatic | 9dpa | 325.0974665 | 310.3180391 | 317.7077528 | -0.068436783 |
| homeostatic | 9dpa | 46.61256134 | 45.35794762 | 45.98525448 | -0.044305189 |
| homeostatic | 9dpa | 64.38844318 | 71.94874025 | 68.16859172 | 0.160698591 |
| homeostatic | 9dpa | 78.92833309 | 98.61560817 | 88.77197063 | 0.321387375 |
| homeostatic | 9dpa | 24.48280605 | 19.59074116 | 22.03677361 | -0.321914534 |
| homeostatic | 9dpa | 103.2449552 | 99.6717212 | 101.4583382 | -0.052976449 |
| homeostatic | 9dpa | 324.1764679 | 328.3802778 | 326.2783729 | 0.020611893 |
| homeostatic | 9dpa | 94.08629662 | 99.8911374 | 96.98871701 | 0.085561073 |
| homeostatic | 9dpa | 76.80719598 | 78.55812583 | 77.68266091 | 0.026227498 |
| homeostatic | 9dpa | 63.2066574 | 61.07131137 | 62.13898438 | -0.042401061 |
| homeostatic | 9dpa | 295.3163449 | 298.086237 | 296.701291 | 0.011861565 |
| homeostatic | 9dpa | 12.0782764 | 10.28573598 | 11.18200619 | -0.230533371 |
| homeostatic | 9dpa | 25.68818024 | 29.59267898 | 27.64042961 | 0.203437391 |
| homeostatic | 9dpa | 82.6307669 | 78.84356738 | 80.73716714 | -0.064000164 |
| homeostatic | 9dpa | 26.09407952 | 27.09735966 | 26.59571959 | 0.056883873 |
| homeostatic | 9dpa | 190.6923726 | 218.5171788 | 204.6047757 | 0.196398265 |
| homeostatic | 9dpa | 25.97815897 | 23.21843165 | 24.59829531 | -0.160301781 |
| homeostatic | 9dpa | 67.87525164 | 81.80800981 | 74.84163072 | 0.268792292 |
| homeostatic | 9dpa | 181.4687905 | 186.4146996 | 183.941745 | 0.038471618 |
| homeostatic | 9dpa | 85.26978668 | 99.35187347 | 92.31083007 | 0.219785968 |
| homeostatic | 9dpa | 28.01162167 | 27.31384496 | 27.66273332 | -0.045303652 |
| homeostatic | 9dpa | 86.27277945 | 77.02218021 | 81.64747983 | -0.162951414 |
| homeostatic | 9dpa | 137.9773233 | 165.2284519 | 151.6028876 | 0.260035335 |
| homeostatic | 9dpa | 562.6323303 | 555.6751775 | 559.1537539 | -0.016429285 |
| homeostatic | 9dpa | 77.11591676 | 78.10294385 | 77.6094303 | 0.01718287 |
| homeostatic | 9dpa | 91.92110869 | 114.6519568 | 103.2865328 | 0.318510859 |
| homeostatic | 9dpa | 85.47946544 | 95.23910442 | 90.35928493 | 0.156218074 |
| homeostatic | 9dpa | 88.02201408 | 89.50242482 | 88.76221945 | 0.022698498 |
| homeostatic | 9dpa | 29.25183137 | 27.21877439 | 28.23530288 | -0.106859192 |
| homeostatic | 9dpa | 79.41787184 | 82.99104717 | 81.2044595 | 0.066039821 |
| homeostatic | 9dpa | 3051.265815 | 3001.488939 | 3026.377377 | -0.023332314 |
| homeostatic | 9dpa | 69.24518477 | 67.22235955 | 68.23377216 | -0.038316076 |
| homeostatic | 9dpa | 34.9523721 | 29.03306565 | 31.99271888 | -0.268235966 |
| homeostatic | 9dpa | 470.9176299 | 426.6384988 | 448.7780643 | -0.142258125 |
| homeostatic | 9dpa | 22.72998201 | 20.41422263 | 21.57210232 | -0.159212425 |
| homeostatic | 9dpa | 25.97181245 | 22.46959351 | 24.22070298 | -0.211162075 |
| homeostatic | 9dpa | 80.06039247 | 77.03344581 | 78.54691914 | -0.051344541 |
| homeostatic | 9dpa | 36.03905169 | 39.0115921 | 37.5253219 | 0.113798694 |
| homeostatic | 9dpa | 48.76216607 | 45.59197641 | 47.17707124 | -0.09570463 |
| homeostatic | 9dpa | 676.8093178 | 666.150735 | 671.4800264 | -0.023369571 |
| homeostatic | 9dpa | 621.7835378 | 628.2334657 | 625.0085018 | 0.013313894 |
| homeostatic | 9dpa | 33.99004519 | 38.3412905 | 36.16566785 | 0.173202928 |
| homeostatic | 9dpa | 65.488148 | 67.87751534 | 66.68283167 | 0.050632334 |

| | | | | | |
|---|---|---|---|---|---|
| homeostatic | 9dpa | 33.01875465 | 34.49884735 | 33.758801 | 0.057364556 |
| homeostatic | 9dpa | 96.63729889 | 100.9104739 | 98.7738864 | 0.061112169 |
| homeostatic | 9dpa | 30.89338696 | 38.50747183 | 34.70042939 | 0.317180176 |
| homeostatic | 9dpa | 185.7470072 | 193.2594051 | 189.5032061 | 0.054535027 |
| homeostatic | 9dpa | 34.66090267 | 34.04813662 | 34.35451965 | -0.032197424 |
| homeostatic | 9dpa | 60.25918058 | 52.18047278 | 56.21982668 | -0.208130835 |
| homeostatic | 9dpa | 17.92835599 | 21.57854736 | 19.75345167 | 0.268097524 |
| homeostatic | 9dpa | 59.92266254 | 57.3233798 | 58.62302117 | -0.062820753 |
| homeostatic | 9dpa | 138.7314502 | 136.7332016 | 137.7323259 | -0.028336384 |
| homeostatic | 9dpa | 99.37662323 | 104.1508516 | 101.7637374 | 0.071763848 |
| homeostatic | 9dpa | 25.63564322 | 26.2397403 | 25.93769176 | 0.03783092 |
| homeostatic | 9dpa | 47.89095431 | 53.59278767 | 50.74187099 | 0.161445696 |
| homeostatic | 9dpa | 23.67211649 | 26.29245742 | 24.98228695 | 0.15069688 |
| homeostatic | 9dpa | 51.44709154 | 49.09744281 | 50.27226717 | -0.06197917 |
| homeostatic | 9dpa | 15.74598456 | 19.03011953 | 17.38805205 | 0.270447939 |
| homeostatic | 9dpa | 64.97657081 | 63.03676561 | 64.00666821 | -0.036721911 |
| homeostatic | 9dpa | 511.2827119 | 502.0285417 | 506.6556268 | -0.026287492 |
| homeostatic | 9dpa | 18.6164415 | 19.86028631 | 19.23836391 | 0.090868949 |
| homeostatic | 9dpa | 341.0939767 | 337.9076487 | 339.5008127 | -0.00891168 |
| homeostatic | 9dpa | 4489.499993 | 4512.558842 | 4501.029417 | 0.00734947 |
| homeostatic | 9dpa | 134.0478404 | 144.5090907 | 139.2784655 | 0.108847645 |
| homeostatic | 9dpa | 54.96617614 | 45.82850235 | 50.39733924 | -0.262741329 |
| homeostatic | 9dpa | 38.39380379 | 40.74384802 | 39.56882591 | 0.078533386 |
| homeostatic | 9dpa | 39.82292525 | 38.9839777 | 39.40345148 | -0.036432455 |
| homeostatic | 9dpa | 107.8367648 | 104.9224851 | 106.3796249 | -0.033177303 |
| homeostatic | 9dpa | 23.12700124 | 25.03334631 | 24.08017377 | 0.115188516 |
| homeostatic | 9dpa | 134.3295045 | 119.8861215 | 127.107813 | -0.163945061 |
| homeostatic | 9dpa | 921.845935 | 925.4010436 | 923.6234893 | 0.006327243 |
| homeostatic | 9dpa | 43.99011411 | 49.10979255 | 46.54995333 | 0.15875201 |
| homeostatic | 9dpa | 847.2522359 | 887.8224123 | 867.5373241 | 0.06782188 |
| homeostatic | 9dpa | 93386.70583 | 92334.07117 | 92860.3885 | -0.016345784 |
| homeostatic | 9dpa | 63.11542579 | 67.91356611 | 65.51449595 | 0.105926107 |
| homeostatic | 9dpa | 41.8726792 | 45.86698374 | 43.86983147 | 0.131123016 |
| homeostatic | 9dpa | 45.2458237 | 43.72889667 | 44.48736018 | -0.056690143 |
| homeostatic | 9dpa | 159.7415947 | 157.4271844 | 158.5843895 | -0.016071048 |
| homeostatic | 9dpa | 27.28540016 | 33.8943576 | 30.58987888 | 0.312635274 |
| homeostatic | 9dpa | 33.73980739 | 34.05484441 | 33.8973259 | 0.02825989 |
| homeostatic | 9dpa | 14.27380119 | 17.19854883 | 15.73617501 | 0.267989062 |
| homeostatic | 9dpa | 59.82644613 | 62.13475795 | 60.98060204 | 0.057247876 |
| homeostatic | 9dpa | 51.82057144 | 45.01667207 | 48.41862176 | -0.202534424 |
| homeostatic | 9dpa | 83.05197294 | 80.92105662 | 81.98651478 | -0.038433222 |
| homeostatic | 9dpa | 34.1940893 | 36.3043704 | 35.24922985 | 0.084094674 |
| homeostatic | 9dpa | 51.54597345 | 52.04839363 | 51.79718354 | 0.031822896 |
| homeostatic | 9dpa | 25.4960815 | 29.29270329 | 27.3943924 | 0.202601748 |
| homeostatic | 9dpa | 26.19329559 | 25.02554861 | 25.6094221 | -0.060509 |

| | | | | | |
|---|---|---|---|---|---|
| homeostatic | 9dpa | 255.2184931 | 251.4665438 | 253.3425184 | -0.021589321 |
| homeostatic | 9dpa | 16.66667645 | 19.2699862 | 17.96833132 | 0.205909146 |
| homeostatic | 9dpa | 254.9265345 | 251.7798814 | 253.353208 | -0.017229936 |
| homeostatic | 9dpa | 324.402326 | 321.1728805 | 322.7876033 | -0.015512193 |
| homeostatic | 9dpa | 94.85958344 | 90.81873754 | 92.83916049 | -0.064324457 |
| homeostatic | 9dpa | 171.2646851 | 167.9607748 | 169.61273 | -0.029531004 |
| homeostatic | 9dpa | 326.4202126 | 323.6692508 | 325.0447317 | -0.01724558 |
| homeostatic | 9dpa | 47.55263959 | 54.72291808 | 51.13777883 | 0.202965898 |
| homeostatic | 9dpa | 36.10417207 | 34.87163068 | 35.48790137 | -0.054713284 |
| homeostatic | 9dpa | 180.3361336 | 178.1553655 | 179.2457496 | -0.02207593 |
| homeostatic | 9dpa | 29.49065274 | 35.27326393 | 32.38195834 | 0.258621567 |
| homeostatic | 9dpa | 590.6314567 | 599.4711672 | 595.0513119 | 0.022155615 |
| homeostatic | 9dpa | 30.3074745 | 27.31798507 | 28.81272979 | -0.148761892 |
| homeostatic | 9dpa | 47.31014245 | 54.38033246 | 50.84523746 | 0.201662018 |
| homeostatic | 9dpa | 116.7790433 | 120.1183432 | 118.4486933 | 0.043477755 |
| homeostatic | 9dpa | 42.92560608 | 41.17677642 | 42.05119125 | -0.047339561 |
| homeostatic | 9dpa | 128.8875384 | 126.1400817 | 127.51381 | -0.034719379 |
| homeostatic | 9dpa | 45.18558803 | 48.65067814 | 46.91813309 | 0.107088816 |
| homeostatic | 9dpa | 55.4663469 | 48.20836418 | 51.83735554 | -0.201858928 |
| homeostatic | 9dpa | 333.5680773 | 329.2282957 | 331.3981865 | -0.01143427 |
| homeostatic | 9dpa | 527.2993372 | 532.4716442 | 529.8854907 | 0.014420105 |
| homeostatic | 9dpa | 519.8678771 | 521.8384881 | 520.8531826 | 0.00895305 |
| homeostatic | 9dpa | 82.04618538 | 68.59887083 | 75.3225281 | -0.257694083 |
| homeostatic | 9dpa | 53.71874207 | 44.87014917 | 49.29444562 | -0.260043347 |
| homeostatic | 9dpa | 24.93697503 | 20.16948173 | 22.55322838 | -0.308340585 |
| homeostatic | 9dpa | 154.8224628 | 148.4686925 | 151.6455777 | -0.060127089 |
| homeostatic | 9dpa | 91.70106349 | 89.81766517 | 90.75936433 | -0.026207851 |
| homeostatic | 9dpa | 115.8411062 | 114.0964549 | 114.9687806 | -0.027377344 |
| homeostatic | 9dpa | 93.1129578 | 90.36138927 | 91.73717353 | -0.033016987 |
| homeostatic | 9dpa | 38.18689483 | 35.17961 | 36.68325242 | -0.121020474 |
| homeostatic | 9dpa | 102.7019066 | 99.34216026 | 101.0220334 | -0.048314026 |
| homeostatic | 9dpa | 63.38867088 | 72.75910415 | 68.07388752 | 0.199664889 |
| homeostatic | 9dpa | 4585.541843 | 4620.395052 | 4602.968447 | 0.010602861 |
| homeostatic | 9dpa | 171.0199983 | 173.7259858 | 172.3729921 | 0.020793676 |
| homeostatic | 9dpa | 68.67288216 | 66.61632708 | 67.64460462 | -0.038205615 |
| homeostatic | 9dpa | 23.30255667 | 22.27685073 | 22.7897037 | -0.06812374 |
| homeostatic | 9dpa | 192.8729398 | 160.930406 | 176.9016729 | -0.261001095 |
| homeostatic | 9dpa | 43.7748657 | 46.18772766 | 44.98129668 | 0.079406644 |
| homeostatic | 9dpa | 34.01760545 | 40.47532953 | 37.24646749 | 0.25121383 |
| homeostatic | 9dpa | 106.7660886 | 108.9608449 | 107.8634668 | 0.022895899 |
| homeostatic | 9dpa | 24.1643059 | 19.52936285 | 21.84683437 | -0.306675504 |
| homeostatic | 9dpa | 87.72939093 | 81.24978457 | 84.48958775 | -0.112445322 |
| homeostatic | 9dpa | 30.80042908 | 33.06838731 | 31.9344082 | 0.101208254 |
| homeostatic | 9dpa | 32.85784164 | 26.54768805 | 29.70276485 | -0.306196697 |
| homeostatic | 9dpa | 110.3165572 | 107.1574654 | 108.7370113 | -0.04394171 |

| | | | | | |
|---|---|---|---|---|---|
| homeostatic | 9dpa | 29.7719158 | 30.41099169 | 30.09145374 | 0.028572007 |
| homeostatic | 9dpa | 47.8892519 | 53.38214585 | 50.63569887 | 0.155026353 |
| homeostatic | 9dpa | 2036.077738 | 2085.633367 | 2060.855553 | 0.034813535 |
| homeostatic | 9dpa | 92.68590512 | 94.42039548 | 93.5531503 | 0.033015593 |
| homeostatic | 9dpa | 51.30964203 | 51.82188811 | 51.56576507 | 0.01977707 |
| homeostatic | 9dpa | 46.90091701 | 47.83168416 | 47.36630059 | 0.023273187 |
| homeostatic | 9dpa | 12.72753317 | 10.57029943 | 11.6489163 | -0.268692021 |
| homeostatic | 9dpa | 85.12741167 | 98.13804999 | 91.63273083 | 0.204769487 |
| homeostatic | 9dpa | 40.12558992 | 32.48755419 | 36.30657205 | -0.305132565 |
| homeostatic | 9dpa | 40.12558992 | 32.48755419 | 36.30657205 | -0.305132565 |
| homeostatic | 9dpa | 25.34205808 | 22.58263398 | 23.96234603 | -0.166247894 |
| homeostatic | 9dpa | 135.0893738 | 130.4227291 | 132.7560514 | -0.05348665 |
| homeostatic | 9dpa | 426.5645709 | 432.3247568 | 429.4446639 | 0.022273046 |
| homeostatic | 9dpa | 39.87060889 | 37.11913513 | 38.49487201 | -0.102420449 |
| homeostatic | 9dpa | 397.2532872 | 411.7572954 | 404.5052913 | 0.052003462 |
| homeostatic | 9dpa | 119.9744916 | 124.7719147 | 122.3732032 | 0.053181303 |
| homeostatic | 9dpa | 109.9144091 | 114.6049394 | 112.2596743 | 0.058313954 |
| homeostatic | 9dpa | 14.14405067 | 17.4590761 | 15.80156339 | 0.304672828 |
| homeostatic | 9dpa | 58.08886636 | 59.55004482 | 58.81945559 | 0.03443502 |
| homeostatic | 9dpa | 180.090032 | 175.8082983 | 177.9491652 | -0.035476078 |
| homeostatic | 9dpa | 28.63839521 | 35.35809269 | 31.99824395 | 0.303885266 |
| homeostatic | 9dpa | 43.74726181 | 43.37001409 | 43.55863795 | -0.020359189 |
| homeostatic | 9dpa | 118.7256569 | 116.2331717 | 117.4794143 | -0.022504474 |
| homeostatic | 9dpa | 2249.118898 | 2264.802541 | 2256.960719 | 0.01111187 |
| homeostatic | 9dpa | 454.6408888 | 447.4578264 | 451.0493576 | -0.024196524 |
| homeostatic | 9dpa | 52.4475491 | 64.72129936 | 58.58442423 | 0.303196581 |
| homeostatic | 9dpa | 39.09081154 | 39.83328702 | 39.46204928 | 0.024331263 |
| homeostatic | 9dpa | 14.06269857 | 11.70603641 | 12.88436749 | -0.267475451 |
| homeostatic | 9dpa | 57.50437651 | 50.09636197 | 53.80036924 | -0.199866066 |
| homeostatic | 9dpa | 17.51612187 | 19.18706007 | 18.35159097 | 0.126289116 |
| homeostatic | 9dpa | 17.51612187 | 19.18706007 | 18.35159097 | 0.126289116 |
| homeostatic | 9dpa | 17.51612187 | 19.18706007 | 18.35159097 | 0.126289116 |
| homeostatic | 9dpa | 110.9641788 | 136.8377593 | 123.9009691 | 0.302280006 |
| homeostatic | 9dpa | 180.0776164 | 178.2732776 | 179.175447 | -0.018273747 |
| homeostatic | 9dpa | 83.78201228 | 93.36684761 | 88.57442994 | 0.157667135 |
| homeostatic | 9dpa | 32.51575983 | 33.64909499 | 33.08242741 | 0.038080992 |
| homeostatic | 9dpa | 1090.274898 | 1070.547686 | 1080.411292 | -0.02707912 |
| homeostatic | 9dpa | 108.6061866 | 111.8515986 | 110.2288926 | 0.046285844 |
| homeostatic | 9dpa | 952.3231921 | 940.4710868 | 946.3971394 | -0.017034021 |
| homeostatic | 9dpa | 32.95442393 | 32.48742126 | 32.7209226 | -0.029202702 |
| homeostatic | 9dpa | 43.1600754 | 36.3704396 | 39.7652575 | -0.246556231 |
| homeostatic | 9dpa | 100.2706915 | 107.6957453 | 103.9832184 | 0.103036854 |
| homeostatic | 9dpa | 120.6390744 | 108.1295714 | 114.3843229 | -0.157592197 |
| homeostatic | 9dpa | 1332.593453 | 1352.455302 | 1342.524378 | 0.022021656 |
| homeostatic | 9dpa | 56.66973809 | 49.39201238 | 53.03087524 | -0.19946524 |

| | | | | | |
|---|---|---|---|---|---|
| homeostatic | 9dpa | 1007.278663 | 1001.360349 | 1004.319506 | -0.007625996 |
| homeostatic | 9dpa | 2950.253111 | 2912.040823 | 2931.146967 | -0.018893514 |
| homeostatic | 9dpa | 179.0026566 | 175.3116634 | 177.15716 | -0.031122593 |
| homeostatic | 9dpa | 152.91723 | 151.7123501 | 152.31479 | -0.016666065 |
| homeostatic | 9dpa | 52.41618779 | 42.55109265 | 47.48364022 | -0.300126207 |
| homeostatic | 9dpa | 78.21198504 | 77.01949512 | 77.61574008 | -0.029095982 |
| homeostatic | 9dpa | 73.23642954 | 74.43699458 | 73.83671206 | 0.033511666 |
| homeostatic | 9dpa | 77.05053093 | 74.90215637 | 75.97634365 | -0.039348808 |
| homeostatic | 9dpa | 103.6988149 | 100.7661249 | 102.2324699 | -0.034530366 |
| homeostatic | 9dpa | 139.780103 | 151.6479476 | 145.7140253 | 0.116708371 |
| homeostatic | 9dpa | 72.55901706 | 80.64654722 | 76.60278214 | 0.15270104 |
| homeostatic | 9dpa | 251.1261685 | 258.1747256 | 254.650447 | 0.040426721 |
| homeostatic | 9dpa | 65.70606474 | 70.07543934 | 67.89075204 | 0.095760055 |
| homeostatic | 9dpa | 518.0756606 | 525.122726 | 521.5991933 | 0.018439548 |
| homeostatic | 9dpa | 143.7261959 | 146.7555659 | 145.2408809 | 0.026922822 |
| homeostatic | 9dpa | 60.27177519 | 57.81027992 | 59.04102755 | -0.062859162 |
| homeostatic | 9dpa | 46.69377928 | 48.10764714 | 47.40071321 | 0.029884412 |
| homeostatic | 9dpa | 761.9528551 | 749.9620407 | 755.9574479 | -0.024675071 |
| homeostatic | 9dpa | 620.0433243 | 626.8907702 | 623.4670473 | 0.013523226 |
| homeostatic | 9dpa | 93.03910428 | 95.75478385 | 94.39694407 | 0.032522054 |
| homeostatic | 9dpa | 70.63710023 | 78.35907246 | 74.49808635 | 0.150960206 |
| homeostatic | 9dpa | 113.7545379 | 115.9140367 | 114.8342873 | 0.020071049 |
| homeostatic | 9dpa | 41.60902118 | 44.64906129 | 43.12904123 | 0.101064139 |
| homeostatic | 9dpa | 309.9503315 | 311.055127 | 310.5027292 | 0.011497371 |
| homeostatic | 9dpa | 126.6759957 | 136.8024435 | 131.7392196 | 0.110283184 |
| homeostatic | 9dpa | 31.16112531 | 29.15726504 | 30.15919517 | -0.094871306 |
| homeostatic | 9dpa | 340.318062 | 337.4205923 | 338.8693271 | -0.009367003 |
| homeostatic | 9dpa | 131.2180803 | 130.2353589 | 130.7267196 | -0.011727625 |
| homeostatic | 9dpa | 315.8002395 | 316.652017 | 316.2261283 | 0.008147816 |
| homeostatic | 9dpa | 21.80961863 | 24.18227503 | 22.99594683 | 0.146029818 |
| homeostatic | 9dpa | 26.28725029 | 24.37099497 | 25.32912263 | -0.105244522 |
| homeostatic | 9dpa | 83.72000212 | 75.61548308 | 79.6677426 | -0.146980592 |
| homeostatic | 9dpa | 42.81501173 | 37.32313632 | 40.06907403 | -0.19805983 |
| homeostatic | 9dpa | 11.72595709 | 14.43800046 | 13.08197877 | 0.298438718 |
| homeostatic | 9dpa | 45.97318156 | 49.36761546 | 47.67039851 | 0.101556917 |
| homeostatic | 9dpa | 181.9148224 | 185.0258537 | 183.4703381 | 0.025069734 |
| homeostatic | 9dpa | 37.3859097 | 36.74631132 | 37.06611051 | -0.030180012 |
| homeostatic | 9dpa | 13.52995049 | 16.63046646 | 15.08020847 | 0.297348998 |
| homeostatic | 9dpa | 43.58610453 | 51.79674761 | 47.69142607 | 0.247764764 |
| homeostatic | 9dpa | 51.1867555 | 41.69134008 | 46.43904779 | -0.296566713 |
| homeostatic | 9dpa | 349.8018254 | 346.1373846 | 347.969605 | -0.015559497 |
| homeostatic | 9dpa | 121.1732991 | 123.8220276 | 122.4976634 | 0.022673903 |
| homeostatic | 9dpa | 25.90937644 | 27.55277617 | 26.73107631 | 0.076715591 |
| homeostatic | 9dpa | 77.88937895 | 77.41734611 | 77.65336253 | -0.014454406 |
| homeostatic | 9dpa | 56.30069218 | 60.94948478 | 58.62508848 | 0.113209649 |

| | | | | | |
|---|---|---|---|---|---|
| homeostatic | 9dpa | 136.928571 | 139.6269644 | 138.2777677 | 0.024215826 |
| homeostatic | 9dpa | 76.53314674 | 71.10256573 | 73.81785624 | -0.105476201 |
| homeostatic | 9dpa | 19.24381731 | 21.44619466 | 20.34500598 | 0.154353911 |
| homeostatic | 9dpa | 44.54115169 | 45.31213391 | 44.9266428 | 0.024342524 |
| homeostatic | 9dpa | 56.95642427 | 67.7499175 | 62.35317088 | 0.249927155 |
| homeostatic | 9dpa | 147.9350384 | 146.9379396 | 147.436489 | -0.010368806 |
| homeostatic | 9dpa | 31.38607167 | 30.3540176 | 30.87004464 | -0.032743002 |
| homeostatic | 9dpa | 35.15738054 | 40.34429858 | 37.75083956 | 0.197245235 |
| homeostatic | 9dpa | 38.57447947 | 40.45131713 | 39.5128983 | 0.062177148 |
| homeostatic | 9dpa | 1399.570938 | 1406.08752 | 1402.829229 | 0.007338698 |
| homeostatic | 9dpa | 25.78893626 | 21.02548895 | 23.4072126 | -0.294405591 |
| homeostatic | 9dpa | 763.0081543 | 780.8857488 | 771.9469515 | 0.033433567 |
| homeostatic | 9dpa | 98.1803176 | 102.0708025 | 100.12556 | 0.057218517 |
| homeostatic | 9dpa | 68.74475278 | 64.02040422 | 66.3825785 | -0.105211145 |
| homeostatic | 9dpa | 71.15410893 | 66.05455513 | 68.60433203 | -0.109323186 |
| homeostatic | 9dpa | 65.96692273 | 63.38024007 | 64.6735814 | -0.059564569 |
| homeostatic | 9dpa | 24.45642471 | 29.03779191 | 26.74710831 | 0.24800478 |
| homeostatic | 9dpa | 52.04603271 | 48.31881146 | 50.18242208 | -0.106159906 |
| homeostatic | 9dpa | 18.51645438 | 16.2058348 | 17.36114459 | -0.193882692 |
| homeostatic | 9dpa | 63.61385844 | 57.47209437 | 60.54297641 | -0.14735933 |
| homeostatic | 9dpa | 186.6147817 | 185.172711 | 185.8937463 | -0.010382428 |
| homeostatic | 9dpa | 2049.412765 | 2036.165676 | 2042.789221 | -0.008761669 |
| homeostatic | 9dpa | 20.55403603 | 19.13565762 | 19.84484683 | -0.104440433 |
| homeostatic | 9dpa | 181.9230961 | 184.5031597 | 183.2131279 | 0.02038997 |
| homeostatic | 9dpa | 23.79122315 | 26.33711066 | 25.06416691 | 0.146242586 |
| homeostatic | 9dpa | 59.03045451 | 70.15318784 | 64.59182118 | 0.248532741 |
| homeostatic | 9dpa | 72.28696904 | 65.03125613 | 68.65911259 | -0.153292284 |
| homeostatic | 9dpa | 1060.917096 | 1053.924511 | 1057.420803 | -0.008358225 |
| homeostatic | 9dpa | 40.99223753 | 39.76120201 | 40.37671977 | -0.0513656 |
| homeostatic | 9dpa | 94.16569782 | 93.24530419 | 93.70550101 | -0.02062674 |
| homeostatic | 9dpa | 38.81894918 | 44.35224818 | 41.58559868 | 0.190923087 |
| homeostatic | 9dpa | 27.39381246 | 25.56568669 | 26.47974958 | -0.100426687 |
| homeostatic | 9dpa | 30.1431011 | 32.30904434 | 31.22607272 | 0.099336005 |
| homeostatic | 9dpa | 151.6958701 | 179.16426 | 165.4300651 | 0.240104457 |
| homeostatic | 9dpa | 47.3624865 | 48.11639442 | 47.73944046 | 0.027431452 |
| homeostatic | 9dpa | 65.14939508 | 63.45532786 | 64.30236147 | -0.028532467 |
| homeostatic | 9dpa | 353.3471229 | 344.4374057 | 348.8922643 | -0.038390167 |
| homeostatic | 9dpa | 29.17086818 | 27.72564059 | 28.44825438 | -0.074052498 |
| homeostatic | 9dpa | 1695.119108 | 1802.398394 | 1748.758751 | 0.088620262 |
| homeostatic | 9dpa | 66.31807378 | 65.25359682 | 65.7858353 | -0.018095427 |
| homeostatic | 9dpa | 44.09615799 | 53.8843008 | 48.99022939 | 0.289408708 |
| homeostatic | 9dpa | 40.43515987 | 39.41181871 | 39.92348929 | -0.032751429 |
| homeostatic | 9dpa | 21.87354159 | 18.48053548 | 20.17703854 | -0.241328737 |
| homeostatic | 9dpa | 614.2527415 | 627.4607037 | 620.8567226 | 0.031117608 |
| homeostatic | 9dpa | 42.16470008 | 43.31464298 | 42.73967153 | 0.049558519 |

| | | | | | |
|---|---|---|---|---|---|
| homeostatic | 9dpa | 130.3503158 | 134.7478785 | 132.5490971 | 0.048476751 |
| homeostatic | 9dpa | 52.86698973 | 46.37493874 | 49.62096423 | -0.188687113 |
| homeostatic | 9dpa | 123.4622282 | 125.6304722 | 124.5463502 | 0.018326739 |
| homeostatic | 9dpa | 134.308155 | 130.1659364 | 132.2370457 | -0.042072822 |
| homeostatic | 9dpa | 116.8018276 | 95.63418588 | 106.2180067 | -0.288506649 |
| homeostatic | 9dpa | 427.5463905 | 392.2546768 | 409.9005337 | -0.124200477 |
| homeostatic | 9dpa | 42.95486403 | 50.85468811 | 46.90477607 | 0.242969295 |
| homeostatic | 9dpa | 40.24693645 | 42.86580865 | 41.55637255 | 0.091526352 |
| homeostatic | 9dpa | 40.6813645 | 41.2245749 | 40.9529697 | 0.031444864 |
| homeostatic | 9dpa | 91.32948453 | 94.54358675 | 92.93653564 | 0.051701986 |
| homeostatic | 9dpa | 35.62590382 | 30.14828306 | 32.88709344 | -0.24028271 |
| homeostatic | 9dpa | 17.58893564 | 20.80786279 | 19.19839922 | 0.241406436 |
| homeostatic | 9dpa | 313.5618663 | 309.3604805 | 311.4611734 | -0.02191203 |
| homeostatic | 9dpa | 5300.150494 | 5358.493795 | 5329.322144 | 0.015895662 |
| homeostatic | 9dpa | 1801.495968 | 1809.541215 | 1805.518592 | 0.007454416 |
| homeostatic | 9dpa | 22.8178822 | 20.00902406 | 21.41345313 | -0.191181042 |
| homeostatic | 9dpa | 18.91559026 | 23.04138963 | 20.97848995 | 0.286293874 |
| homeostatic | 9dpa | 63.77090949 | 72.74308521 | 68.25699735 | 0.18904589 |
| homeostatic | 9dpa | 26.15790428 | 22.11562564 | 24.13676496 | -0.243083685 |
| homeostatic | 9dpa | 25.85789275 | 22.76219242 | 24.31004259 | -0.183660533 |
| homeostatic | 9dpa | 28.91384226 | 29.836659 | 29.37525063 | 0.033114368 |
| homeostatic | 9dpa | 522.1757659 | 526.966639 | 524.5712025 | 0.011330578 |
| homeostatic | 9dpa | 152.9732724 | 151.3339463 | 152.1536094 | -0.016778599 |
| homeostatic | 9dpa | 66.2900623 | 73.20106921 | 69.74556576 | 0.143582994 |
| homeostatic | 9dpa | 35.19363415 | 34.16702509 | 34.68032962 | -0.041244793 |
| homeostatic | 9dpa | 117.5905531 | 123.2293951 | 120.4099741 | 0.067663011 |
| homeostatic | 9dpa | 779.5763172 | 774.8169098 | 777.1966135 | -0.007002361 |
| homeostatic | 9dpa | 78.45613099 | 84.16772676 | 81.31192887 | 0.100793744 |
| homeostatic | 9dpa | 32.9984725 | 29.9687694 | 31.48362095 | -0.140082969 |
| homeostatic | 9dpa | 72.59767109 | 77.69977582 | 75.14872345 | 0.097467495 |
| homeostatic | 9dpa | 25.61609926 | 22.57965026 | 24.09787476 | -0.180367452 |
| homeostatic | 9dpa | 293.5356955 | 298.2427124 | 295.889204 | 0.02381274 |
| homeostatic | 9dpa | 65.47100492 | 70.10694743 | 67.78897618 | 0.101509252 |
| homeostatic | 9dpa | 70.20939559 | 61.64299616 | 65.92619588 | -0.187097136 |
| homeostatic | 9dpa | 19.84674932 | 17.48545419 | 18.66610176 | -0.181223769 |
| homeostatic | 9dpa | 143.2230538 | 133.768966 | 138.4960099 | -0.097915085 |
| homeostatic | 9dpa | 74.93546687 | 79.98962736 | 77.46254711 | 0.09459201 |
| homeostatic | 9dpa | 132.5810111 | 131.1998831 | 131.8904471 | -0.016980462 |
| homeostatic | 9dpa | 16.11265169 | 13.22952114 | 14.67108641 | -0.283635468 |
| homeostatic | 9dpa | 26.97330058 | 23.71154009 | 25.34242033 | -0.183232716 |
| homeostatic | 9dpa | 264.605652 | 266.5919712 | 265.5988116 | 0.017434779 |
| homeostatic | 9dpa | 55.60960717 | 57.35555627 | 56.48258172 | 0.038733399 |
| homeostatic | 9dpa | 70.81200965 | 75.99674935 | 73.4043795 | 0.103233539 |
| homeostatic | 9dpa | 22.79945377 | 19.31666263 | 21.0580582 | -0.236583442 |
| homeostatic | 9dpa | 19.73294737 | 23.26861335 | 21.50078036 | 0.23832475 |

| | | | | | |
|---|---|---|---|---|---|
| homeostatic | 9dpa | 78.05893425 | 85.9673638 | 82.01314902 | 0.139445552 |
| homeostatic | 9dpa | 432.9933668 | 435.8038898 | 434.3986283 | 0.011704873 |
| homeostatic | 9dpa | 116.8959615 | 114.6743313 | 115.7851464 | -0.022131427 |
| homeostatic | 9dpa | 58.58906456 | 60.30756959 | 59.44831707 | 0.035804756 |
| homeostatic | 9dpa | 39.0845962 | 46.06892398 | 42.57676009 | 0.236924764 |
| homeostatic | 9dpa | 63.83679473 | 62.07288758 | 62.95484115 | -0.042616929 |
| homeostatic | 9dpa | 38.43109992 | 41.33961086 | 39.88535539 | 0.104224426 |
| homeostatic | 9dpa | 513.6471825 | 472.6192148 | 493.1331986 | -0.120209654 |
| homeostatic | 9dpa | 24.91145728 | 21.948707 | 23.43008214 | -0.183594667 |
| homeostatic | 9dpa | 69.65052428 | 82.07884944 | 75.86468686 | 0.236569642 |
| homeostatic | 9dpa | 271.4826063 | 263.0591256 | 267.270866 | -0.046587247 |
| homeostatic | 9dpa | 38.68536795 | 41.72901218 | 40.20719007 | 0.108545392 |
| homeostatic | 9dpa | 95.43469692 | 94.96122121 | 95.19795906 | -0.017070059 |
| homeostatic | 9dpa | 30.01101098 | 31.29366313 | 30.65233705 | 0.059465075 |
| homeostatic | 9dpa | 27.31901128 | 25.56304034 | 26.44102581 | -0.099198541 |
| homeostatic | 9dpa | 254.856956 | 246.7904003 | 250.8236782 | -0.047340979 |
| homeostatic | 9dpa | 62.5737527 | 56.6566707 | 59.6152117 | -0.143824486 |
| homeostatic | 9dpa | 368.5222374 | 377.9748827 | 373.2485601 | 0.03571852 |
| homeostatic | 9dpa | 517.0914418 | 520.585838 | 518.8386399 | 0.008618326 |
| homeostatic | 9dpa | 254.7633731 | 257.8321606 | 256.2977668 | 0.02044924 |
| homeostatic | 9dpa | 45.78454033 | 46.8668786 | 46.32570946 | 0.031584068 |
| homeostatic | 9dpa | 2114.242807 | 2125.764121 | 2120.003464 | 0.008515576 |
| homeostatic | 9dpa | 1789.698951 | 1840.607038 | 1815.152995 | 0.040116491 |
| homeostatic | 9dpa | 26.58834402 | 25.514784 | 26.05156401 | -0.048711709 |
| homeostatic | 9dpa | 92.93548521 | 99.79101766 | 96.36325144 | 0.103477156 |
| homeostatic | 9dpa | 132.1496699 | 131.0637088 | 131.6066894 | -0.012703498 |
| homeostatic | 9dpa | 48.20123457 | 39.72776705 | 43.96450081 | -0.279856997 |
| homeostatic | 9dpa | 31.56861066 | 30.63221741 | 31.10041404 | -0.035031498 |
| homeostatic | 9dpa | 13.48835226 | 15.90936637 | 14.69885932 | 0.239765458 |
| homeostatic | 9dpa | 144.3102656 | 146.8904986 | 145.6003821 | 0.020624926 |
| homeostatic | 9dpa | 21.03805548 | 19.92804774 | 20.48305161 | -0.060514333 |
| homeostatic | 9dpa | 54.6572931 | 60.36056037 | 57.50892674 | 0.142045599 |
| homeostatic | 9dpa | 36.54286131 | 32.1398924 | 34.34137685 | -0.183325589 |
| homeostatic | 9dpa | 28.60610878 | 31.62684677 | 30.11647777 | 0.141345182 |
| homeostatic | 9dpa | 125.7429228 | 127.6088684 | 126.6758956 | 0.020766319 |
| homeostatic | 9dpa | 560.0909597 | 552.5915896 | 556.3412746 | -0.017997518 |
| homeostatic | 9dpa | 77346.1802 | 76451.30683 | 76898.74351 | -0.01677192 |
| homeostatic | 9dpa | 33.80147749 | 39.62261127 | 36.71204438 | 0.229222616 |
| homeostatic | 9dpa | 19091.90828 | 19179.95804 | 19135.93316 | 0.006678665 |
| homeostatic | 9dpa | 63.64474295 | 72.1510546 | 67.89789878 | 0.182029717 |
| homeostatic | 9dpa | 168.1061043 | 166.6930266 | 167.3995655 | -0.011377097 |
| homeostatic | 9dpa | 32.23292776 | 30.14095513 | 31.18694144 | -0.100301483 |
| homeostatic | 9dpa | 15.75607265 | 13.38469531 | 14.57038398 | -0.235023299 |
| homeostatic | 9dpa | 56.0742153 | 54.1937092 | 55.13396225 | -0.049006239 |
| homeostatic | 9dpa | 52.68523934 | 51.08632962 | 51.88578448 | -0.04850568 |

| | | | | | |
|---|---|---|---|---|---|
| homeostatic | 9dpa | 64.6831506 | 57.03697364 | 60.86006212 | -0.180173207 |
| homeostatic | 9dpa | 146647.692 | 148771.8268 | 147709.7594 | 0.020748943 |
| homeostatic | 9dpa | 43.19528951 | 43.96100084 | 43.57814517 | 0.022446008 |
| homeostatic | 9dpa | 52.84004587 | 60.08741481 | 56.46373034 | 0.184333472 |
| homeostatic | 9dpa | 31.920401 | 36.17326582 | 34.04683341 | 0.181662417 |
| homeostatic | 9dpa | 309.5937289 | 313.4632318 | 311.5284803 | 0.020646524 |
| homeostatic | 9dpa | 193.189189 | 195.03852 | 194.1138545 | 0.00908928 |
| homeostatic | 9dpa | 26.92021468 | 24.9305011 | 25.92535789 | -0.110395656 |
| homeostatic | 9dpa | 17.69115074 | 19.46899442 | 18.58007258 | 0.137744158 |
| homeostatic | 9dpa | 196.2585669 | 198.45258 | 197.3555735 | 0.012951361 |
| homeostatic | 9dpa | 49.8526042 | 51.3690055 | 50.61080485 | 0.040623908 |
| homeostatic | 9dpa | 98.18894555 | 100.0518685 | 99.12040704 | 0.031366227 |
| homeostatic | 9dpa | 26.20784274 | 31.78221364 | 28.99502819 | 0.276656701 |
| homeostatic | 9dpa | 272.2236041 | 294.0715018 | 283.147553 | 0.111437209 |
| homeostatic | 9dpa | 77.28474112 | 65.71430842 | 71.49952477 | -0.23454613 |
| homeostatic | 9dpa | 60.80866394 | 71.35228334 | 66.08047364 | 0.230378794 |
| homeostatic | 9dpa | 14.88588722 | 17.5188438 | 16.20236551 | 0.234529016 |
| homeostatic | 9dpa | 450.2403827 | 446.1355975 | 448.1879901 | -0.010228188 |
| homeostatic | 9dpa | 129.7118443 | 125.171847 | 127.4418457 | -0.04993644 |
| homeostatic | 9dpa | 21.43415466 | 19.57538919 | 20.50477193 | -0.132864116 |
| homeostatic | 9dpa | 34.72687293 | 42.05068782 | 38.38878038 | 0.275817927 |
| homeostatic | 9dpa | 40.02001027 | 46.92789338 | 43.47395182 | 0.229877469 |
| homeostatic | 9dpa | 78.10542783 | 94.53908047 | 86.32225415 | 0.275402368 |
| homeostatic | 9dpa | 27.32465174 | 29.83555238 | 28.58010206 | 0.12828059 |
| homeostatic | 9dpa | 47.8089493 | 39.47851141 | 43.64373035 | -0.275383707 |
| homeostatic | 9dpa | 181.2068957 | 183.7069617 | 182.4569287 | 0.01600393 |
| homeostatic | 9dpa | 1205.338673 | 1194.008813 | 1199.673743 | -0.012359636 |
| homeostatic | 9dpa | 107.6494155 | 104.6762282 | 106.1628219 | -0.045302128 |
| homeostatic | 9dpa | 40.5679256 | 41.44174242 | 41.00483401 | 0.024183269 |
| homeostatic | 9dpa | 148.1531555 | 149.8464691 | 148.9998123 | 0.010956403 |
| homeostatic | 9dpa | 146.9706449 | 148.594475 | 147.7825599 | 0.014711663 |
| homeostatic | 9dpa | 201.2227772 | 194.9768485 | 198.0998129 | -0.046383331 |
| homeostatic | 9dpa | 35.13495742 | 38.5652034 | 36.85008041 | 0.132600832 |
| homeostatic | 9dpa | 627.7153098 | 652.1668214 | 639.9410656 | 0.055026613 |
| homeostatic | 9dpa | 862.8975565 | 857.4058892 | 860.1517229 | -0.010371401 |
| homeostatic | 9dpa | 24.44707015 | 20.83199923 | 22.63953469 | -0.230406892 |
| homeostatic | 9dpa | 14.98126033 | 16.9527043 | 15.96698232 | 0.179197881 |
| homeostatic | 9dpa | 19.02101933 | 15.6948596 | 17.35793946 | -0.274750406 |
| homeostatic | 9dpa | 290.6298715 | 289.889915 | 290.2598933 | -0.008412462 |
| homeostatic | 9dpa | 24.0665882 | 22.49630574 | 23.28144697 | -0.101717541 |
| homeostatic | 9dpa | 32.17078193 | 26.60226039 | 29.38652116 | -0.274282312 |
| homeostatic | 9dpa | 32.17078193 | 26.60226039 | 29.38652116 | -0.274282312 |
| homeostatic | 9dpa | 45.82284205 | 46.15160192 | 45.98722198 | 0.022579673 |
| homeostatic | 9dpa | 614.3156493 | 638.2866708 | 626.30116 | 0.055029826 |
| homeostatic | 9dpa | 83.02065967 | 86.43933962 | 84.72999964 | 0.058966402 |

| | | | | | |
|---|---|---|---|---|---|
| homeostatic | 9dpa | 182.3918377 | 169.1868342 | 175.789336 | -0.108914631 |
| homeostatic | 9dpa | 819.1299992 | 811.4661102 | 815.2980547 | -0.014154713 |
| homeostatic | 9dpa | 38.07481878 | 36.35621543 | 37.21551711 | -0.074849799 |
| homeostatic | 9dpa | 53.42836313 | 60.67352599 | 57.05094456 | 0.183004855 |
| homeostatic | 9dpa | 185.048339 | 186.8698158 | 185.9590774 | 0.018478553 |
| homeostatic | 9dpa | 908.0783434 | 912.4825915 | 910.2804675 | 0.008325145 |
| homeostatic | 9dpa | 48.849319 | 41.74212745 | 45.29572322 | -0.226785995 |
| homeostatic | 9dpa | 16.21904372 | 17.80595086 | 17.01249729 | 0.140309526 |
| homeostatic | 9dpa | 20.43589275 | 19.17141884 | 19.8036558 | -0.098367216 |
| homeostatic | 9dpa | 46.03749827 | 55.61562699 | 50.82656263 | 0.272769585 |
| homeostatic | 9dpa | 1156.599302 | 1169.908287 | 1163.253794 | 0.015385344 |
| homeostatic | 9dpa | 48.51580279 | 47.80475199 | 48.16027739 | -0.029205095 |
| homeostatic | 9dpa | 470.0128556 | 474.5682846 | 472.2905701 | 0.012832539 |
| homeostatic | 9dpa | 1619.624307 | 1607.209547 | 1613.416927 | -0.011141275 |
| homeostatic | 9dpa | 93.51824274 | 90.625949 | 92.07209587 | -0.045840776 |
| homeostatic | 9dpa | 30.66788778 | 37.04840834 | 33.85814806 | 0.272288085 |
| homeostatic | 9dpa | 92.32439065 | 102.2992159 | 97.31180328 | 0.147283046 |
| homeostatic | 9dpa | 41.71422804 | 36.82789853 | 39.27106329 | -0.178304454 |
| homeostatic | 9dpa | 148.24444 | 143.4116945 | 145.8280673 | -0.045804648 |
| homeostatic | 9dpa | 207.1885744 | 212.5760294 | 209.8823019 | 0.037504586 |
| homeostatic | 9dpa | 34.19593736 | 35.51306012 | 34.85449874 | 0.043716488 |
| homeostatic | 9dpa | 132.5102043 | 124.2214568 | 128.3658305 | -0.093195344 |
| homeostatic | 9dpa | 1595.504432 | 1563.205564 | 1579.354998 | -0.029279708 |
| homeostatic | 9dpa | 27.63861786 | 25.25300513 | 26.4458115 | -0.128082623 |
| homeostatic | 9dpa | 20.49935593 | 22.54882976 | 21.52409284 | 0.138473453 |
| homeostatic | 9dpa | 45.32536783 | 37.56239037 | 41.4438791 | -0.271114864 |
| homeostatic | 9dpa | 71.28127312 | 68.82692921 | 70.05410117 | -0.050590158 |
| homeostatic | 9dpa | 35.95332943 | 37.4728154 | 36.71307241 | 0.057946935 |
| homeostatic | 9dpa | 124.8201333 | 120.819028 | 122.8195806 | -0.043894596 |
| homeostatic | 9dpa | 37.08579796 | 38.29504093 | 37.69041944 | 0.037704535 |
| homeostatic | 9dpa | 21.17755551 | 22.07618959 | 21.62687255 | 0.043875737 |
| homeostatic | 9dpa | 88.22338872 | 80.35686202 | 84.29012537 | -0.135643489 |
| homeostatic | 9dpa | 106.601936 | 104.2418667 | 105.4219014 | -0.037849489 |
| homeostatic | 9dpa | 47.66319703 | 46.49151625 | 47.07735664 | -0.038915807 |
| homeostatic | 9dpa | 62.13016457 | 61.82113476 | 61.97564966 | -0.019233638 |
| homeostatic | 9dpa | 205.1228416 | 210.8986037 | 208.0107226 | 0.039753219 |
| homeostatic | 9dpa | 729.3569356 | 726.8715566 | 728.1142461 | -0.006082562 |
| homeostatic | 9dpa | 39.0515698 | 37.97776574 | 38.51466777 | -0.044670124 |
| homeostatic | 9dpa | 99.00562051 | 115.3642343 | 107.1849274 | 0.22039513 |
| homeostatic | 9dpa | 43.95985695 | 49.68714872 | 46.82350284 | 0.176691658 |
| homeostatic | 9dpa | 27.90596436 | 26.07327377 | 26.98961907 | -0.097679228 |
| homeostatic | 9dpa | 768.0618475 | 774.9622922 | 771.5120698 | 0.012297594 |
| homeostatic | 9dpa | 80.65600452 | 75.07541558 | 77.86571005 | -0.102490056 |
| homeostatic | 9dpa | 19515.4395 | 19752.80113 | 19634.12032 | 0.01742532 |
| homeostatic | 9dpa | 99.81890774 | 101.7773598 | 100.7981338 | 0.027944522 |

| | | | | | |
| --- | --- | --- | --- | --- | --- |
| homeostatic | 9dpa | 271.4377799 | 269.9206616 | 270.6792208 | -0.01004284 |
| homeostatic | 9dpa | 28.92942527 | 26.5313475 | 27.73038639 | -0.126192618 |
| homeostatic | 9dpa | 293.7826712 | 292.035622 | 292.9091466 | -0.011119119 |
| homeostatic | 9dpa | 41.51349835 | 42.12842653 | 41.82096244 | 0.031096509 |
| homeostatic | 9dpa | 29.72516258 | 27.07580208 | 28.40048233 | -0.132155507 |
| homeostatic | 9dpa | 135.260999 | 134.0602457 | 134.6606224 | -0.022414737 |
| homeostatic | 9dpa | 229.2549729 | 227.1840814 | 228.2195272 | -0.013866558 |
| homeostatic | 9dpa | 864.2007413 | 885.4271845 | 874.8139629 | 0.034883854 |
| homeostatic | 9dpa | 57.12457846 | 60.39547998 | 58.76002922 | 0.076116617 |
| homeostatic | 9dpa | 26.34676106 | 21.8766124 | 24.11168673 | -0.268163705 |
| homeostatic | 9dpa | 32.87702947 | 33.8271566 | 33.35209304 | 0.028727787 |
| homeostatic | 9dpa | 102.9357102 | 112.643945 | 107.7898276 | 0.130447127 |
| homeostatic | 9dpa | 51.02282453 | 53.40078766 | 52.2118061 | 0.060020476 |
| homeostatic | 9dpa | 77.61494821 | 76.55713671 | 77.08604246 | -0.028911231 |
| homeostatic | 9dpa | 23.02892895 | 25.31665306 | 24.172791 | 0.135348927 |
| homeostatic | 9dpa | 37.52437847 | 36.88585645 | 37.20511746 | -0.021266368 |
| homeostatic | 9dpa | 29.68977781 | 33.56722059 | 31.6284992 | 0.175874533 |
| homeostatic | 9dpa | 35.24865872 | 39.80109569 | 37.5248772 | 0.176775903 |
| homeostatic | 9dpa | 368.4348031 | 375.5203727 | 371.9775879 | 0.028683952 |
| homeostatic | 9dpa | 143.7905582 | 145.228071 | 144.5093146 | 0.010926653 |
| homeostatic | 9dpa | 48.2223862 | 51.20973675 | 49.71606148 | 0.086943575 |
| homeostatic | 9dpa | 162.1524913 | 173.8825328 | 168.017512 | 0.10078596 |
| homeostatic | 9dpa | 975.6574797 | 979.94252 | 977.7999998 | 0.007139614 |
| homeostatic | 9dpa | 23.66727134 | 25.0923098 | 24.37979057 | 0.089841955 |
| homeostatic | 9dpa | 23.50260115 | 20.88525036 | 22.19392575 | -0.169396325 |
| homeostatic | 9dpa | 24.35391089 | 29.29404427 | 26.82397758 | 0.266102998 |
| homeostatic | 9dpa | 18.1653519 | 19.85259611 | 19.00897401 | 0.131984113 |
| homeostatic | 9dpa | 141.91408 | 140.7339496 | 141.3240148 | -0.010958779 |
| homeostatic | 9dpa | 412.4710681 | 413.3470588 | 412.9090634 | 0.009353344 |
| homeostatic | 9dpa | 1107.804377 | 1099.87409 | 1103.839234 | -0.01000245 |
| homeostatic | 9dpa | 130.1566845 | 112.4490315 | 121.302858 | -0.210914779 |
| homeostatic | 9dpa | 80.61444944 | 79.43918824 | 80.02681884 | -0.030284942 |
| homeostatic | 9dpa | 12.67481864 | 10.51889527 | 11.59685695 | -0.265629005 |
| homeostatic | 9dpa | 627.4494309 | 615.6352572 | 621.5423441 | -0.026961315 |
| homeostatic | 9dpa | 713.0409233 | 722.4031916 | 717.7220574 | 0.017735146 |
| homeostatic | 9dpa | 152.3384672 | 142.103342 | 147.2209046 | -0.100483057 |
| homeostatic | 9dpa | 17.96736948 | 16.38460382 | 17.17598665 | -0.135008364 |
| homeostatic | 9dpa | 210.1858684 | 202.9197493 | 206.5528088 | -0.050521316 |
| homeostatic | 9dpa | 71.84104578 | 73.08828239 | 72.46466409 | 0.023845075 |
| homeostatic | 9dpa | 45.6358849 | 40.51513745 | 43.07551118 | -0.172101868 |
| homeostatic | 9dpa | 21.15594096 | 25.37892191 | 23.26743144 | 0.264058732 |
| homeostatic | 9dpa | 15.1327541 | 17.03780555 | 16.08527982 | 0.172899851 |
| homeostatic | 9dpa | 15.1327541 | 17.03780555 | 16.08527982 | 0.172899851 |
| homeostatic | 9dpa | 15.1327541 | 17.03780555 | 16.08527982 | 0.172899851 |
| homeostatic | 9dpa | 684.2080255 | 678.6003388 | 681.4041821 | -0.008487426 |

| | | | | | |
|---|---|---|---|---|---|
| homeostatic | 9dpa | 92.31861836 | 94.53552876 | 93.42707356 | 0.037650121 |
| homeostatic | 9dpa | 59.30860104 | 57.9442567 | 58.62642887 | -0.021234177 |
| homeostatic | 9dpa | 22.79240843 | 21.56092931 | 22.17666887 | -0.082270478 |
| homeostatic | 9dpa | 49.68041205 | 53.30835225 | 51.49438215 | 0.099055878 |
| homeostatic | 9dpa | 27.34836492 | 23.42276651 | 25.38556572 | -0.224094625 |
| homeostatic | 9dpa | 22.25709641 | 19.03736132 | 20.64722887 | -0.225834161 |
| homeostatic | 9dpa | 49.63198466 | 57.70000446 | 53.66599456 | 0.217690075 |
| homeostatic | 9dpa | 163.8822685 | 166.3875702 | 165.1349194 | 0.017605739 |
| homeostatic | 9dpa | 33.22796781 | 28.61194601 | 30.91995691 | -0.216006038 |
| homeostatic | 9dpa | 16.63388118 | 18.74444369 | 17.68916244 | 0.172126487 |
| homeostatic | 9dpa | 167.605276 | 165.6026669 | 166.6039714 | -0.01704464 |
| homeostatic | 9dpa | 88.89651511 | 78.8818179 | 83.88916651 | -0.172151754 |
| homeostatic | 9dpa | 120.4893422 | 122.5683434 | 121.5288428 | 0.022378879 |
| homeostatic | 9dpa | 780.0035641 | 774.5232212 | 777.2633927 | -0.00983719 |
| homeostatic | 9dpa | 85.17995039 | 82.47403825 | 83.82699432 | -0.053087093 |
| homeostatic | 9dpa | 45.07062023 | 52.51338186 | 48.79200104 | 0.220340648 |
| homeostatic | 9dpa | 27.21148312 | 29.03270633 | 28.12209472 | 0.092437493 |
| homeostatic | 9dpa | 13.96278304 | 11.854628 | 12.90870552 | -0.231076749 |
| homeostatic | 9dpa | 505.6554661 | 510.7796787 | 508.2175724 | 0.016001901 |
| homeostatic | 9dpa | 113.1406197 | 123.8340864 | 118.487353 | 0.130764479 |
| homeostatic | 9dpa | 25.54597709 | 26.22741858 | 25.88669783 | 0.038140672 |
| homeostatic | 9dpa | 817.2775295 | 817.9257366 | 817.6016331 | 0.004965896 |
| homeostatic | 9dpa | 41.51087971 | 40.10296431 | 40.80692201 | -0.054904104 |
| homeostatic | 9dpa | 24.61251123 | 21.87356914 | 23.24304018 | -0.171639343 |
| homeostatic | 9dpa | 18.91853195 | 15.76876046 | 17.3436462 | -0.260642504 |
| homeostatic | 9dpa | 77.57331284 | 75.86206205 | 76.71768744 | -0.031812589 |
| homeostatic | 9dpa | 51.20821071 | 45.52438485 | 48.36629778 | -0.169629221 |
| homeostatic | 9dpa | 209.3412589 | 186.848322 | 198.0947905 | -0.163948389 |
| homeostatic | 9dpa | 6833.904373 | 6776.327325 | 6805.115849 | -0.012069668 |
| homeostatic | 9dpa | 64.96428678 | 57.77589731 | 61.37009205 | -0.169273433 |
| homeostatic | 9dpa | 25.07696247 | 22.8497236 | 23.96334304 | -0.136091733 |
| homeostatic | 9dpa | 10.82942287 | 9.016195943 | 9.922809408 | -0.26012528 |
| homeostatic | 9dpa | 29.88246223 | 29.22176411 | 29.55211317 | -0.043634953 |
| homeostatic | 9dpa | 172.642438 | 177.5465426 | 175.0944903 | 0.04133534 |
| homeostatic | 9dpa | 77.03951594 | 79.58764986 | 78.3135829 | 0.04558523 |
| homeostatic | 9dpa | 32.23498017 | 27.70768728 | 29.97133372 | -0.217478908 |
| homeostatic | 9dpa | 64.13420181 | 70.4862637 | 67.31023276 | 0.135472695 |
| homeostatic | 9dpa | 15.04524305 | 18.03029428 | 16.53776866 | 0.258398758 |
| homeostatic | 9dpa | 48.99017775 | 48.79570435 | 48.89294105 | -0.015909875 |
| homeostatic | 9dpa | 21.59463478 | 20.22654307 | 20.91058892 | -0.094079248 |
| homeostatic | 9dpa | 143.4838038 | 141.0000882 | 142.241946 | -0.022361877 |
| homeostatic | 9dpa | 38.80760369 | 39.50855251 | 39.1580781 | 0.028924641 |
| homeostatic | 9dpa | 80.77264214 | 86.70388946 | 83.7382658 | 0.100238537 |
| homeostatic | 9dpa | 148.0507897 | 144.6739038 | 146.3623467 | -0.036216258 |
| homeostatic | 9dpa | 76.59527817 | 65.97159314 | 71.28343566 | -0.214847265 |

| | | | | | |
|---|---|---|---|---|---|
| homeostatic | 9dpa | 18.71643151 | 22.37536036 | 20.54589594 | 0.257636689 |
| homeostatic | 9dpa | 53.24340649 | 51.75759615 | 52.50050132 | -0.049691702 |
| homeostatic | 9dpa | 27.16588657 | 31.50400476 | 29.33494566 | 0.214094156 |
| homeostatic | 9dpa | 3281.491662 | 3296.118011 | 3288.804836 | 0.007058221 |
| homeostatic | 9dpa | 84.17089763 | 86.82448539 | 85.49769151 | 0.045901621 |
| homeostatic | 9dpa | 26.90142971 | 22.51614379 | 24.70878675 | -0.25682948 |
| homeostatic | 9dpa | 21.52739606 | 22.90109763 | 22.21424684 | 0.092846241 |
| homeostatic | 9dpa | 52.01322907 | 55.5498249 | 53.78152698 | 0.094026061 |
| homeostatic | 9dpa | 221.0249777 | 217.7138765 | 219.3694271 | -0.022676575 |
| homeostatic | 9dpa | 441.3778278 | 435.2272912 | 438.3025595 | -0.01708192 |
| homeostatic | 9dpa | 33.502861 | 31.66623658 | 32.58454879 | -0.084473619 |
| homeostatic | 9dpa | 19.15951587 | 17.59373229 | 18.37662408 | -0.128363521 |
| homeostatic | 9dpa | 33.47357889 | 35.58881235 | 34.53119562 | 0.087111197 |
| homeostatic | 9dpa | 71.19756694 | 69.97591836 | 70.58674265 | -0.018137658 |
| homeostatic | 9dpa | 46.68824086 | 50.98064567 | 48.83444326 | 0.127642925 |
| homeostatic | 9dpa | 38.09647096 | 36.90137264 | 37.4989218 | -0.037258712 |
| homeostatic | 9dpa | 436.6647095 | 403.5536443 | 420.1091769 | -0.113998101 |
| homeostatic | 9dpa | 46.22733085 | 38.7175793 | 42.47245508 | -0.255734677 |
| homeostatic | 9dpa | 32.52166905 | 37.64734715 | 35.0845081 | 0.211502104 |
| homeostatic | 9dpa | 35.55974605 | 36.44261992 | 36.00118299 | 0.032439402 |
| homeostatic | 9dpa | 40.4220127 | 34.89799743 | 37.66000506 | -0.211636561 |
| homeostatic | 9dpa | 78.03242358 | 87.94728769 | 82.98985563 | 0.172547113 |
| homeostatic | 9dpa | 182.4998897 | 179.6081669 | 181.0540283 | -0.024288901 |
| homeostatic | 9dpa | 18.46823653 | 21.4665196 | 19.96737806 | 0.216949358 |
| homeostatic | 9dpa | 132.1190521 | 135.5845512 | 133.8518016 | 0.039161771 |
| homeostatic | 9dpa | 102.913721 | 101.0937276 | 102.0037243 | -0.02635361 |
| homeostatic | 9dpa | 12742.30726 | 12495.88047 | 12619.09387 | -0.028204298 |
| homeostatic | 9dpa | 349.7786012 | 357.2208986 | 353.4997499 | 0.031586645 |
| homeostatic | 9dpa | 68.29407029 | 66.26116676 | 67.27761853 | -0.046657988 |
| homeostatic | 9dpa | 23.31542978 | 19.55828532 | 21.43685755 | -0.2550068 |
| homeostatic | 9dpa | 67.58858237 | 69.60940261 | 68.59899249 | 0.033905142 |
| homeostatic | 9dpa | 56.51804163 | 57.39854682 | 56.95829423 | 0.032152558 |
| homeostatic | 9dpa | 25.38729729 | 26.40473701 | 25.89601715 | 0.059650302 |
| homeostatic | 9dpa | 117.2948441 | 106.9707868 | 112.1328154 | -0.132686528 |
| homeostatic | 9dpa | 41.60272105 | 46.70135643 | 44.15203874 | 0.166466016 |
| homeostatic | 9dpa | 690.5266472 | 681.0873539 | 685.8070006 | -0.020777349 |
| homeostatic | 9dpa | 31.51410016 | 30.24774522 | 30.88092269 | -0.047300064 |
| homeostatic | 9dpa | 13.04423287 | 15.19494973 | 14.1195913 | 0.220587189 |
| homeostatic | 9dpa | 53.86306312 | 52.34443854 | 53.10375083 | -0.030741472 |
| homeostatic | 9dpa | 38.88783167 | 36.47863179 | 37.68323173 | -0.089055981 |
| homeostatic | 9dpa | 38.25964308 | 37.89165861 | 38.07565084 | -0.025134904 |
| homeostatic | 9dpa | 38.03531064 | 39.18232876 | 38.6088197 | 0.034534547 |
| homeostatic | 9dpa | 76.18085104 | 73.30645537 | 74.74365321 | -0.053257069 |
| homeostatic | 9dpa | 23.86122783 | 26.07065049 | 24.96593916 | 0.12824112 |
| homeostatic | 9dpa | 49.28659399 | 50.93337585 | 50.10998492 | 0.042737234 |

| | | | | | |
|---|---|---|---|---|---|
| homeostatic | 9dpa | 74.82474458 | 82.13477909 | 78.47976184 | 0.133518189 |
| homeostatic | 9dpa | 54.54383279 | 58.14345631 | 56.34364455 | 0.093786351 |
| homeostatic | 9dpa | 29.36093082 | 24.64505484 | 27.00299283 | -0.25371492 |
| homeostatic | 9dpa | 3412.189974 | 3438.42152 | 3425.305747 | 0.011079841 |
| homeostatic | 9dpa | 944.016132 | 950.5232896 | 947.2697108 | 0.011674471 |
| homeostatic | 9dpa | 41.72925937 | 40.85272162 | 41.2909905 | -0.024944632 |
| homeostatic | 9dpa | 24.7945624 | 27.78015631 | 26.28735935 | 0.16389068 |
| homeostatic | 9dpa | 14.04830201 | 12.04402922 | 13.04616561 | -0.226652643 |
| homeostatic | 9dpa | 29.09563709 | 25.16231754 | 27.12897732 | -0.209810739 |
| homeostatic | 9dpa | 221.5522383 | 226.6789488 | 224.1155936 | 0.034076657 |
| homeostatic | 9dpa | 296.0992905 | 275.0746494 | 285.5869699 | -0.106456577 |
| homeostatic | 9dpa | 24948.18255 | 24721.15009 | 24834.66632 | -0.01314286 |
| homeostatic | 9dpa | 26.15366341 | 28.59882733 | 27.37624537 | 0.132294136 |
| homeostatic | 9dpa | 43.42832595 | 51.73687731 | 47.58260163 | 0.25272358 |
| homeostatic | 9dpa | 144.399598 | 135.0599765 | 139.7297872 | -0.096143076 |
| homeostatic | 9dpa | 26.74532087 | 25.9830623 | 26.36419159 | -0.047796288 |
| homeostatic | 9dpa | 208.5548363 | 210.2756642 | 209.4152502 | 0.008944935 |
| homeostatic | 9dpa | 1104.585669 | 1116.899881 | 1110.742775 | 0.01533131 |
| homeostatic | 9dpa | 15.7179552 | 16.89619745 | 16.30707633 | 0.092818237 |
| homeostatic | 9dpa | 86.69458793 | 88.13853351 | 87.41656072 | 0.022708805 |
| homeostatic | 9dpa | 26.44519142 | 24.88341627 | 25.66430384 | -0.083809815 |
| homeostatic | 9dpa | 26.44519142 | 24.88341627 | 25.66430384 | -0.083809815 |
| homeostatic | 9dpa | 33.07226544 | 39.42216884 | 36.24721714 | 0.252316194 |
| homeostatic | 9dpa | 190.4050923 | 187.5800555 | 188.9925739 | -0.024869155 |
| homeostatic | 9dpa | 137.9434213 | 133.3561987 | 135.64981 | -0.046711821 |
| homeostatic | 9dpa | 52.14505597 | 50.75296439 | 51.44901018 | -0.038437667 |
| homeostatic | 9dpa | 407.8346653 | 413.1237915 | 410.4792284 | 0.019411465 |
| homeostatic | 9dpa | 33.40364251 | 31.56931873 | 32.48648062 | -0.075455614 |
| homeostatic | 9dpa | 28.48100007 | 27.96545419 | 28.22322713 | -0.032370735 |
| homeostatic | 9dpa | 47.8089493 | 55.4519797 | 51.6304645 | 0.213438299 |
| homeostatic | 9dpa | 964.4931922 | 950.9402515 | 957.7167219 | -0.021548808 |
| homeostatic | 9dpa | 52.08512367 | 50.41187785 | 51.24850076 | -0.052520837 |
| homeostatic | 9dpa | 28.27139275 | 27.19248867 | 27.73194071 | -0.064987543 |
| homeostatic | 9dpa | 52.65054821 | 59.11509686 | 55.88282254 | 0.16607163 |
| homeostatic | 9dpa | 86.37474869 | 87.98435274 | 87.17955072 | 0.026218592 |
| homeostatic | 9dpa | 14.54585442 | 12.18856118 | 13.3672078 | -0.251570198 |
| homeostatic | 9dpa | 509.8900148 | 504.1651781 | 507.0275964 | -0.016251415 |
| homeostatic | 9dpa | 121.2522294 | 118.6232757 | 119.9377525 | -0.029817845 |
| homeostatic | 9dpa | 32.37449669 | 32.9731664 | 32.67383155 | 0.032114614 |
| homeostatic | 9dpa | 15.57996749 | 18.51915298 | 17.04956023 | 0.250931498 |
| homeostatic | 9dpa | 139.0753944 | 127.1699284 | 133.1226614 | -0.129273778 |
| homeostatic | 9dpa | 832.2295524 | 840.7815566 | 836.5055545 | 0.012051948 |
| homeostatic | 9dpa | 32.39372374 | 31.09471616 | 31.74421995 | -0.060678638 |
| homeostatic | 9dpa | 85.34027756 | 85.24597699 | 85.29312728 | -0.015630337 |
| homeostatic | 9dpa | 50.86554953 | 55.52105892 | 53.19330423 | 0.126502685 |

| | | | | | |
|---|---|---|---|---|---|
| homeostatic | 9dpa | 1666.718978 | 1681.315318 | 1674.017148 | 0.013157421 |
| homeostatic | 9dpa | 45.14606376 | 39.07547513 | 42.11076945 | -0.209352256 |
| homeostatic | 9dpa | 492.6931322 | 497.3974556 | 495.0452939 | 0.015585713 |
| homeostatic | 9dpa | 190.0428324 | 197.6931334 | 193.8679829 | 0.058308844 |
| homeostatic | 9dpa | 637.2149878 | 634.2321573 | 635.7235725 | -0.007044576 |
| homeostatic | 9dpa | 81.70578123 | 74.72690304 | 78.21634214 | -0.129031695 |
| homeostatic | 9dpa | 40.21898062 | 38.57856054 | 39.39877058 | -0.058672275 |
| homeostatic | 9dpa | 85.31976933 | 83.05026133 | 84.18501533 | -0.037516972 |
| homeostatic | 9dpa | 36.65146382 | 35.42636355 | 36.03891369 | -0.046640989 |
| homeostatic | 9dpa | 40.73438893 | 41.9340276 | 41.33420827 | 0.041495711 |
| homeostatic | 9dpa | 60.2726376 | 67.545305 | 63.9089713 | 0.164416007 |
| homeostatic | 9dpa | 76.80674908 | 76.52948072 | 76.6681149 | -0.015503353 |
| homeostatic | 9dpa | 32.44847407 | 37.33845051 | 34.89346229 | 0.203047376 |
| homeostatic | 9dpa | 147.8950112 | 154.8295279 | 151.3622695 | 0.064622853 |
| homeostatic | 9dpa | 17.98431146 | 21.39187456 | 19.68809301 | 0.248631527 |
| homeostatic | 9dpa | 38.40121266 | 40.68890649 | 39.54505957 | 0.079924001 |
| homeostatic | 9dpa | 35.0776081 | 33.02837923 | 34.05299366 | -0.086599311 |
| homeostatic | 9dpa | 29.7249096 | 25.05905306 | 27.39198133 | -0.248126118 |
| homeostatic | 9dpa | 39.49739409 | 39.39611353 | 39.44675381 | -0.019403245 |
| homeostatic | 9dpa | 58.14747697 | 63.29355492 | 60.72051594 | 0.121904114 |
| homeostatic | 9dpa | 14.46711267 | 17.17719694 | 15.8221548 | 0.248351742 |
| homeostatic | 9dpa | 42.87896207 | 46.98032402 | 44.92964304 | 0.131503248 |
| homeostatic | 9dpa | 115.1656958 | 117.3641068 | 116.2649013 | 0.022884176 |
| homeostatic | 9dpa | 112.2762052 | 103.0551889 | 107.6656971 | -0.122918663 |
| homeostatic | 9dpa | 304.733983 | 308.8749213 | 306.8044522 | 0.016835213 |
| homeostatic | 9dpa | 234.576113 | 238.7378526 | 236.6569828 | 0.022320283 |
| homeostatic | 9dpa | 80.67016935 | 82.45084949 | 81.56050942 | 0.037008728 |
| homeostatic | 9dpa | 139.9597906 | 152.6683912 | 146.3140909 | 0.125972847 |
| homeostatic | 9dpa | 78.61976274 | 72.38499541 | 75.50237907 | -0.118854224 |
| homeostatic | 9dpa | 80.6254765 | 76.06400904 | 78.34474277 | -0.085628054 |
| homeostatic | 9dpa | 32.70212036 | 29.95469743 | 31.32840889 | -0.123284167 |
| homeostatic | 9dpa | 40.40971461 | 42.27087066 | 41.34029263 | 0.057454196 |
| homeostatic | 9dpa | 133.4458296 | 145.3901605 | 139.4179951 | 0.123881226 |
| homeostatic | 9dpa | 17.79688576 | 15.37873929 | 16.58781252 | -0.208421401 |
| homeostatic | 9dpa | 25.40336111 | 29.29901757 | 27.35118934 | 0.205516318 |
| homeostatic | 9dpa | 87.30627523 | 89.18002334 | 88.24314929 | 0.027604246 |
| homeostatic | 9dpa | 90.85594506 | 99.05899415 | 94.95746961 | 0.123856691 |
| homeostatic | 9dpa | 24.16968467 | 27.00481888 | 25.58725178 | 0.158699292 |
| homeostatic | 9dpa | 26.83206916 | 28.61797299 | 27.72502108 | 0.089167126 |
| homeostatic | 9dpa | 16.61905585 | 14.37340507 | 15.49623046 | -0.208804325 |
| homeostatic | 9dpa | 128.616829 | 129.7515208 | 129.1841749 | 0.012140634 |
| homeostatic | 9dpa | 26.62409539 | 22.45947384 | 24.54178461 | -0.245760401 |
| homeostatic | 9dpa | 40.61789697 | 41.9479913 | 41.28294413 | 0.04415208 |
| homeostatic | 9dpa | 235.6790541 | 250.2650912 | 242.9720726 | 0.086720097 |
| homeostatic | 9dpa | 38.75217661 | 40.21748438 | 39.48483049 | 0.037508469 |

| | | | | | |
|---|---|---|---|---|---|
| homeostatic | 9dpa | 64.60050411 | 67.23148479 | 65.91599445 | 0.056831237 |
| homeostatic | 9dpa | 24.80255405 | 23.17360854 | 23.98808129 | -0.093542965 |
| homeostatic | 9dpa | 84.58838489 | 82.33506713 | 83.46172601 | -0.044148586 |
| homeostatic | 9dpa | 883.5309846 | 889.6663003 | 886.5986425 | 0.010779632 |
| homeostatic | 9dpa | 988.3996006 | 977.4712078 | 982.9354042 | -0.014522486 |
| homeostatic | 9dpa | 36.82669645 | 41.04580177 | 38.93624911 | 0.157648823 |
| homeostatic | 9dpa | 17.90007018 | 16.81514748 | 17.35760883 | -0.094513569 |
| homeostatic | 9dpa | 16.93322275 | 19.51558077 | 18.22440176 | 0.20792619 |
| homeostatic | 9dpa | 22.04712596 | 20.93988947 | 21.49350771 | -0.07846717 |
| homeostatic | 9dpa | 14.50369484 | 15.83779796 | 15.1707464 | 0.127567635 |
| homeostatic | 9dpa | 390.9945815 | 416.7102271 | 403.8524043 | 0.091878257 |
| homeostatic | 9dpa | 26.67184926 | 29.84197186 | 28.25691056 | 0.162396058 |
| homeostatic | 9dpa | 101.6170912 | 95.89180754 | 98.75444939 | -0.084746925 |
| homeostatic | 9dpa | 48.94738522 | 45.91346524 | 47.43042523 | -0.089618689 |
| homeostatic | 9dpa | 100.7613774 | 99.112657 | 99.93701722 | -0.022342629 |
| homeostatic | 9dpa | 204.9679279 | 205.3075984 | 205.1377631 | 0.009410834 |
| homeostatic | 9dpa | 475.4591632 | 472.8937496 | 474.1764564 | -0.00743428 |
| homeostatic | 9dpa | 38.24964189 | 36.04544704 | 37.14754447 | -0.086962359 |
| homeostatic | 9dpa | 56.13375103 | 54.01237364 | 55.07306234 | -0.054181283 |
| homeostatic | 9dpa | 112.5105781 | 119.9795302 | 116.2450542 | 0.091743226 |
| homeostatic | 9dpa | 88.56652389 | 104.8759097 | 96.72121678 | 0.243675332 |
| homeostatic | 9dpa | 75.1975893 | 76.90680349 | 76.0521964 | 0.038132382 |
| homeostatic | 9dpa | 214.8569911 | 218.8138753 | 216.8354332 | 0.027364391 |
| homeostatic | 9dpa | 30.07054341 | 32.10245483 | 31.08649912 | 0.089911469 |
| homeostatic | 9dpa | 160.4077636 | 158.3803138 | 159.3940387 | -0.011837926 |
| homeostatic | 9dpa | 17.76494844 | 17.26492981 | 17.51493913 | -0.047841538 |
| homeostatic | 9dpa | 59.03786996 | 66.05845977 | 62.54816486 | 0.160945313 |
| homeostatic | 9dpa | 26.44210791 | 27.22394739 | 26.83302765 | 0.050016981 |
| homeostatic | 9dpa | 259.4502404 | 225.0525207 | 242.2513805 | -0.205306443 |
| homeostatic | 9dpa | 240.067367 | 234.9229331 | 237.49515 | -0.031380669 |
| homeostatic | 9dpa | 23.05023601 | 25.79479542 | 24.42251572 | 0.159481682 |
| homeostatic | 9dpa | 2696.538842 | 2682.495246 | 2689.517044 | -0.006735041 |
| homeostatic | 9dpa | 23.17079248 | 20.15331979 | 21.66205614 | -0.202187072 |
| homeostatic | 9dpa | 49.10558745 | 49.97948834 | 49.5425379 | 0.018665236 |
| homeostatic | 9dpa | 38.19956743 | 38.95660066 | 38.57808405 | 0.020427702 |
| homeostatic | 9dpa | 5400.788285 | 5356.313147 | 5378.550716 | -0.011901524 |
| homeostatic | 9dpa | 236.1093779 | 239.6731476 | 237.8912627 | 0.024886901 |
| homeostatic | 9dpa | 20.16774135 | 17.03059234 | 18.59916685 | -0.242249836 |
| homeostatic | 9dpa | 25.83678903 | 24.91150696 | 25.37414799 | -0.06282424 |
| homeostatic | 9dpa | 37.49710438 | 36.81782271 | 37.15746355 | -0.021565826 |
| homeostatic | 9dpa | 41.74740022 | 38.50502296 | 40.12621159 | -0.11513577 |
| homeostatic | 9dpa | 57.1316892 | 63.90214256 | 60.51691588 | 0.161879137 |
| homeostatic | 9dpa | 107.313666 | 104.947194 | 106.13043 | -0.027749486 |
| homeostatic | 9dpa | 51.87337999 | 56.14783515 | 54.01060757 | 0.114685934 |
| homeostatic | 9dpa | 18.60809445 | 21.53696826 | 20.07253136 | 0.20878269 |

| | | | | | |
|---|---|---|---|---|---|
| homeostatic | 9dpa | 134.2987986 | 132.3484447 | 133.3236216 | -0.011919471 |
| homeostatic | 9dpa | 55.30048765 | 53.57817239 | 54.43933002 | -0.03776416 |
| homeostatic | 9dpa | 137.8830288 | 139.5142612 | 138.698645 | 0.010818782 |
| homeostatic | 9dpa | 14.82846984 | 17.12262943 | 15.97554963 | 0.205368703 |
| homeostatic | 9dpa | 33.25839951 | 28.16065974 | 30.70952963 | -0.239722194 |
| homeostatic | 9dpa | 600.3689637 | 579.6436169 | 590.0062903 | -0.051090935 |
| homeostatic | 9dpa | 7736.460405 | 7766.661065 | 7751.560735 | 0.005547041 |
| homeostatic | 9dpa | 72.5511589 | 76.94533044 | 74.74824467 | 0.084594709 |
| homeostatic | 9dpa | 32.71105749 | 29.42059553 | 31.06582651 | -0.153643523 |
| homeostatic | 9dpa | 38.3873665 | 39.40205719 | 38.89471184 | 0.03022923 |
| homeostatic | 9dpa | 40.69455759 | 44.05443748 | 42.37449753 | 0.116648501 |
| homeostatic | 9dpa | 20.86082055 | 20.15698856 | 20.50890455 | -0.056188499 |
| homeostatic | 9dpa | 25.14172189 | 24.31442786 | 24.72807488 | -0.035299209 |
| homeostatic | 9dpa | 88.41044524 | 83.79729305 | 86.10386915 | -0.076617533 |
| homeostatic | 9dpa | 26.0425409 | 24.03622411 | 25.03938251 | -0.115397841 |
| homeostatic | 9dpa | 1034.451026 | 1023.016572 | 1028.733799 | -0.014519219 |
| homeostatic | 9dpa | 55.06895252 | 59.74632092 | 57.40763672 | 0.117912478 |
| homeostatic | 9dpa | 70.56790277 | 72.75318181 | 71.66054229 | 0.0428551 |
| homeostatic | 9dpa | 86.22640053 | 96.22647437 | 91.22643745 | 0.158696303 |
| homeostatic | 9dpa | 702.9506996 | 697.9902794 | 700.4704895 | -0.009321427 |
| homeostatic | 9dpa | 54.67552456 | 55.5223054 | 55.09891498 | 0.018320261 |
| homeostatic | 9dpa | 94.83480991 | 93.75187421 | 94.29334206 | -0.023566775 |
| homeostatic | 9dpa | 23.56846196 | 27.00603227 | 25.28724712 | 0.197040002 |
| homeostatic | 9dpa | 59.10531545 | 56.94291856 | 58.02411701 | -0.052086837 |
| homeostatic | 9dpa | 20.53655397 | 21.65148674 | 21.09402036 | 0.076956636 |
| homeostatic | 9dpa | 23.03602896 | 27.19824052 | 25.11713474 | 0.237807305 |
| homeostatic | 9dpa | 203.4275711 | 225.2146194 | 214.3210953 | 0.146531153 |
| homeostatic | 9dpa | 15.10844472 | 17.84924201 | 16.47884336 | 0.237858892 |
| homeostatic | 9dpa | 188.5013451 | 184.0806262 | 186.2909857 | -0.036376374 |
| homeostatic | 9dpa | 126.2153433 | 128.8224287 | 127.518886 | 0.024609048 |
| homeostatic | 9dpa | 20.61405828 | 22.96349608 | 21.78877718 | 0.154264464 |
| homeostatic | 9dpa | 102.4946634 | 100.5722783 | 101.5334709 | -0.024209274 |
| homeostatic | 9dpa | 701.4313091 | 705.0078766 | 703.2195929 | 0.007743525 |
| homeostatic | 9dpa | 39.0273416 | 40.02091239 | 39.524127 | 0.026570402 |
| homeostatic | 9dpa | 30.23833521 | 26.36246191 | 28.30039856 | -0.197067071 |
| homeostatic | 9dpa | 111.9941661 | 110.972275 | 111.4832205 | -0.020439377 |
| homeostatic | 9dpa | 71.89679277 | 69.02078083 | 70.4587868 | -0.05396685 |
| homeostatic | 9dpa | 36.16465959 | 34.02039591 | 35.09252775 | -0.088196286 |
| homeostatic | 9dpa | 41.62558948 | 38.26626067 | 39.94592508 | -0.121452158 |
| homeostatic | 9dpa | 17.99623907 | 20.62422813 | 19.3102336 | 0.197439619 |
| homeostatic | 9dpa | 29.34535294 | 25.5458885 | 27.44562072 | -0.198002809 |
| homeostatic | 9dpa | 94.35566899 | 89.08512829 | 91.72039864 | -0.082797319 |
| homeostatic | 9dpa | 74.09595393 | 72.82536525 | 73.46065959 | -0.025477267 |
| homeostatic | 9dpa | 237.4891986 | 230.016965 | 233.7530818 | -0.047270199 |
| homeostatic | 9dpa | 52.22608049 | 61.47927678 | 56.85267863 | 0.235606461 |

| | | | | | |
|---|---|---|---|---|---|
| homeostatic | 9dpa | 22.8428954 | 21.13881596 | 21.99085568 | -0.11452325 |
| homeostatic | 9dpa | 99.95140707 | 100.0911192 | 100.0212631 | -0.01032479 |
| homeostatic | 9dpa | 87.35237707 | 97.24413859 | 92.29825783 | 0.154551891 |
| homeostatic | 9dpa | 54.10368657 | 57.0651397 | 55.58441313 | 0.080085999 |
| homeostatic | 9dpa | 21.80424451 | 23.03096526 | 22.41760489 | 0.07907693 |
| homeostatic | 9dpa | 50.27140937 | 54.50483958 | 52.38812447 | 0.1153593 |
| homeostatic | 9dpa | 1153.421715 | 1158.642458 | 1156.032087 | 0.006501991 |
| homeostatic | 9dpa | 37.17281855 | 32.41471286 | 34.79376571 | -0.19753033 |
| homeostatic | 9dpa | 48.15216618 | 49.27873896 | 48.71545257 | 0.03547218 |
| homeostatic | 9dpa | 120.3334995 | 125.0688136 | 122.7011566 | 0.053203899 |
| homeostatic | 9dpa | 22.07687293 | 23.43433316 | 22.75560305 | 0.089114725 |
| homeostatic | 9dpa | 69.00822831 | 71.79818431 | 70.40320631 | 0.051071845 |
| homeostatic | 9dpa | 21.81839422 | 19.64171174 | 20.73005298 | -0.150604272 |
| homeostatic | 9dpa | 38.92006705 | 43.16057708 | 41.04032206 | 0.14950106 |
| homeostatic | 9dpa | 58.55875642 | 56.13051582 | 57.34463612 | -0.062968707 |
| homeostatic | 9dpa | 172.1520592 | 174.6722154 | 173.4121373 | 0.015556248 |
| homeostatic | 9dpa | 821.1244408 | 827.0288428 | 824.0766418 | 0.012557459 |
| homeostatic | 9dpa | 80.54970533 | 78.72318996 | 79.63644764 | -0.032669629 |
| homeostatic | 9dpa | 140.434077 | 148.6730154 | 144.5535462 | 0.082447668 |
| homeostatic | 9dpa | 42.51821769 | 41.16913731 | 41.8436775 | -0.044933502 |
| homeostatic | 9dpa | 122.8613022 | 125.651654 | 124.2564781 | 0.026619916 |
| homeostatic | 9dpa | 21.18816475 | 18.44634346 | 19.8172541 | -0.19865996 |
| homeostatic | 9dpa | 21.35453853 | 24.43778122 | 22.89615987 | 0.193767018 |
| homeostatic | 9dpa | 30.10400794 | 29.16251994 | 29.63326394 | -0.036687488 |
| homeostatic | 9dpa | 42.0773613 | 41.45451113 | 41.76593622 | -0.024004715 |
| homeostatic | 9dpa | 320.4040308 | 322.5952947 | 321.4996628 | 0.007535543 |
| homeostatic | 9dpa | 28.36404454 | 26.88985182 | 27.62694818 | -0.078235757 |
| homeostatic | 9dpa | 41.16413137 | 43.470123 | 42.31712719 | 0.079936693 |
| homeostatic | 9dpa | 43.91824807 | 43.57238459 | 43.74531633 | -0.019395884 |
| homeostatic | 9dpa | 36.50009804 | 31.8726893 | 34.18639367 | -0.195716762 |
| homeostatic | 9dpa | 16.11496719 | 13.70200404 | 14.90848562 | -0.233542058 |
| homeostatic | 9dpa | 139.7284565 | 147.2866387 | 143.5075476 | 0.076840861 |
| homeostatic | 9dpa | 464.4113682 | 469.3944962 | 466.9029322 | 0.013914108 |
| homeostatic | 9dpa | 42.36944348 | 47.04760356 | 44.70852352 | 0.151521626 |
| homeostatic | 9dpa | 75.0477797 | 76.14426235 | 75.59602103 | 0.013019932 |
| homeostatic | 9dpa | 38.63667146 | 36.65689428 | 37.64678287 | -0.075619263 |
| homeostatic | 9dpa | 1320.077451 | 1310.64912 | 1315.363285 | -0.009527668 |
| homeostatic | 9dpa | 38.99933744 | 42.23337502 | 40.61635623 | 0.115089684 |
| homeostatic | 9dpa | 390.5606792 | 394.8864114 | 392.7235453 | 0.016485279 |
| homeostatic | 9dpa | 78.59638732 | 83.14000699 | 80.86819715 | 0.080548406 |
| homeostatic | 9dpa | 64.36541248 | 56.23007028 | 60.29774138 | -0.195706054 |
| homeostatic | 9dpa | 201.3021627 | 182.4817099 | 191.8919363 | -0.141798817 |
| homeostatic | 9dpa | 201.8146395 | 175.3190219 | 188.5668307 | -0.203242769 |
| homeostatic | 9dpa | 97.48107718 | 99.47151246 | 98.47629482 | 0.02795129 |
| homeostatic | 9dpa | 124.9211138 | 123.7213813 | 124.3212475 | -0.014523583 |

| | | | | | |
| --- | --- | --- | --- | --- | --- |
| homeostatic | 9dpa | 48.31416763 | 47.39028908 | 47.85222835 | -0.032212366 |
| homeostatic | 9dpa | 81.87805877 | 75.61548308 | 78.74677092 | -0.115056565 |
| homeostatic | 9dpa | 1272.462642 | 1288.491937 | 1280.47729 | 0.01826032 |
| homeostatic | 9dpa | 119.9598644 | 117.9893756 | 118.97462 | -0.023562908 |
| homeostatic | 9dpa | 173.4467421 | 172.2720136 | 172.8593778 | -0.009802715 |
| homeostatic | 9dpa | 54.30473045 | 63.70358854 | 59.0041595 | 0.23055502 |
| homeostatic | 9dpa | 98.17600044 | 101.2344908 | 99.70524561 | 0.046428844 |
| homeostatic | 9dpa | 33.2151604 | 34.86838755 | 34.04177398 | 0.058283338 |
| homeostatic | 9dpa | 34.08375927 | 38.82870873 | 36.456234 | 0.189255739 |
| homeostatic | 9dpa | 39.95468991 | 37.87896203 | 38.91682597 | -0.073238603 |
| homeostatic | 9dpa | 256.3521804 | 258.0838794 | 257.2180299 | 0.010930985 |
| homeostatic | 9dpa | 94.59252741 | 88.78379729 | 91.68816235 | -0.091238885 |
| homeostatic | 9dpa | 39.38483745 | 37.40144222 | 38.39313983 | -0.078443773 |
| homeostatic | 9dpa | 206.8067243 | 204.2543379 | 205.5305311 | -0.016265608 |
| homeostatic | 9dpa | 1671.4123 | 1634.265433 | 1652.838867 | -0.032742431 |
| homeostatic | 9dpa | 7473.923337 | 7506.132007 | 7490.027672 | 0.006341256 |
| homeostatic | 9dpa | 42.91944849 | 41.33420626 | 42.12682737 | -0.048260435 |
| homeostatic | 9dpa | 16.26433608 | 18.56737791 | 17.41585699 | 0.192094134 |
| homeostatic | 9dpa | 43.29002557 | 46.80197032 | 45.04599795 | 0.113065854 |
| homeostatic | 9dpa | 95.90314012 | 96.75279578 | 96.32796795 | 0.01543411 |
| homeostatic | 9dpa | 148.9567815 | 139.9938568 | 144.4753192 | -0.089713463 |
| homeostatic | 9dpa | 21.35453853 | 24.32212571 | 22.83833212 | 0.188573088 |
| homeostatic | 9dpa | 37.93121027 | 40.73574791 | 39.33347909 | 0.100207665 |
| homeostatic | 9dpa | 21.26973809 | 23.71767103 | 22.49370456 | 0.153382122 |
| homeostatic | 9dpa | 306.6960018 | 303.8336715 | 305.2648366 | -0.013582208 |
| homeostatic | 9dpa | 106.0726269 | 120.7718555 | 113.4222412 | 0.18724135 |
| homeostatic | 9dpa | 102.8934425 | 106.0839885 | 104.4887155 | 0.045615248 |
| homeostatic | 9dpa | 45.37156294 | 38.74359762 | 42.05758028 | -0.227777724 |
| homeostatic | 9dpa | 34.85629818 | 31.52596945 | 33.19113381 | -0.144901984 |
| homeostatic | 9dpa | 41.84246496 | 41.12600713 | 41.48423604 | -0.028927333 |
| homeostatic | 9dpa | 101.4447257 | 99.85873568 | 100.6517307 | -0.027462151 |
| homeostatic | 9dpa | 97.15229685 | 99.62477872 | 98.38853779 | 0.030366612 |
| homeostatic | 9dpa | 161.2359885 | 164.9111318 | 163.0735602 | 0.033576187 |
| homeostatic | 9dpa | 168.2109395 | 165.2550765 | 166.733008 | -0.029931109 |
| homeostatic | 9dpa | 60.55550389 | 58.5338617 | 59.54468279 | -0.046452716 |
| homeostatic | 9dpa | 32.91231734 | 28.90685996 | 30.90958865 | -0.187191949 |
| homeostatic | 9dpa | 711.1324353 | 717.6187299 | 714.3755826 | 0.011859371 |
| homeostatic | 9dpa | 73.02235203 | 77.3603309 | 75.19134146 | 0.082921416 |
| homeostatic | 9dpa | 75.21525339 | 69.27467134 | 72.24496237 | -0.11797955 |
| homeostatic | 9dpa | 26.12861253 | 23.60256112 | 24.86558682 | -0.149598942 |
| homeostatic | 9dpa | 1491.242958 | 1510.669535 | 1500.956246 | 0.019285901 |
| homeostatic | 9dpa | 13.08242956 | 12.04896911 | 12.56569933 | -0.119515993 |
| homeostatic | 9dpa | 28.34784478 | 28.31416998 | 28.33100738 | -0.025277018 |
| homeostatic | 9dpa | 81.44000983 | 83.11388154 | 82.27694569 | 0.027680495 |
| homeostatic | 9dpa | 36215.08133 | 35931.42584 | 36073.25359 | -0.011283465 |

| | | | | | |
|---|---|---|---|---|---|
| homeostatic | 9dpa | 54.45785772 | 55.43028203 | 54.94406987 | 0.027588034 |
| homeostatic | 9dpa | 99.44446645 | 98.63990493 | 99.04218569 | -0.011516282 |
| homeostatic | 9dpa | 23.56024048 | 22.85303139 | 23.20663594 | -0.051384741 |
| homeostatic | 9dpa | 687.9571538 | 683.1873875 | 685.5722707 | -0.006280155 |
| homeostatic | 9dpa | 41.08637497 | 42.26025546 | 41.67331522 | 0.03830254 |
| homeostatic | 9dpa | 21.22417545 | 20.11192416 | 20.6680498 | -0.077517801 |
| homeostatic | 9dpa | 6390.644428 | 6365.986024 | 6378.315226 | -0.005637028 |
| homeostatic | 9dpa | 163.6302885 | 167.0395092 | 165.3348988 | 0.029326119 |
| homeostatic | 9dpa | 22974.93186 | 22865.55823 | 22920.24504 | -0.006883854 |
| homeostatic | 9dpa | 30.18852385 | 31.33828848 | 30.76340617 | 0.047508386 |
| homeostatic | 9dpa | 151.99371 | 161.0432205 | 156.5184652 | 0.083364029 |
| homeostatic | 9dpa | 328.3714493 | 324.2550681 | 326.3132587 | -0.017603994 |
| homeostatic | 9dpa | 137.133513 | 129.4316582 | 133.2825856 | -0.083528887 |
| homeostatic | 9dpa | 70.37726898 | 66.56263956 | 68.46995427 | -0.082467176 |
| homeostatic | 9dpa | 17.31976015 | 18.48431151 | 17.90203583 | 0.092597958 |
| homeostatic | 9dpa | 18.27567009 | 21.39187456 | 19.83377233 | 0.225129688 |
| homeostatic | 9dpa | 45.63155655 | 46.8429221 | 46.23723932 | 0.032190214 |
| homeostatic | 9dpa | 18.51326102 | 17.13251103 | 17.82288603 | -0.107400567 |
| homeostatic | 9dpa | 19.84392739 | 23.19068288 | 21.51730513 | 0.224594133 |
| homeostatic | 9dpa | 91.0181821 | 106.2957923 | 98.65698722 | 0.224036771 |
| homeostatic | 9dpa | 86.2476807 | 77.73146891 | 81.9895748 | -0.150073524 |
| homeostatic | 9dpa | 31.14410617 | 28.03853279 | 29.59131948 | -0.150193766 |
| homeostatic | 9dpa | 133.225981 | 135.5681625 | 134.3970718 | 0.0277738 |
| homeostatic | 9dpa | 27.14528662 | 27.61891822 | 27.38210242 | 0.023945797 |
| homeostatic | 9dpa | 69.19434545 | 68.35814843 | 68.77624694 | -0.022618869 |
| homeostatic | 9dpa | 16.68051101 | 18.02760846 | 17.35405974 | 0.113091302 |
| homeostatic | 9dpa | 53.77135836 | 61.16026496 | 57.46581166 | 0.185804252 |
| homeostatic | 9dpa | 64.36772582 | 67.19858027 | 65.78315305 | 0.060621444 |
| homeostatic | 9dpa | 24.96953451 | 26.49113598 | 25.73033524 | 0.083220396 |
| homeostatic | 9dpa | 10.59846122 | 12.38961402 | 11.49403762 | 0.223911726 |
| homeostatic | 9dpa | 16.16800676 | 17.38003225 | 16.77401951 | 0.108414202 |
| homeostatic | 9dpa | 78.24948904 | 74.42198846 | 76.33573875 | -0.071053736 |
| homeostatic | 9dpa | 5466.195457 | 5429.875948 | 5448.035703 | -0.009760353 |
| homeostatic | 9dpa | 120.6192633 | 122.7973017 | 121.7082825 | 0.031931293 |
| homeostatic | 9dpa | 27.39930739 | 31.21648749 | 29.30789744 | 0.186519313 |
| homeostatic | 9dpa | 69.72692462 | 63.01033399 | 66.3686293 | -0.146179171 |
| homeostatic | 9dpa | 29.33244915 | 28.29618866 | 28.81431891 | -0.058625255 |
| homeostatic | 9dpa | 43.65349726 | 45.43138028 | 44.54243877 | 0.061394369 |
| homeostatic | 9dpa | 18.05788527 | 17.05465624 | 17.55627075 | -0.0897567 |
| homeostatic | 9dpa | 19.50683627 | 17.65109564 | 18.57896595 | -0.143482983 |
| homeostatic | 9dpa | 23.76239518 | 26.20130825 | 24.98185172 | 0.142318457 |
| homeostatic | 9dpa | 228.3692052 | 207.9821313 | 218.1756682 | -0.13490353 |
| homeostatic | 9dpa | 36.34996476 | 33.66194671 | 35.00595574 | -0.108718484 |
| homeostatic | 9dpa | 56.9027822 | 64.75753948 | 60.83016084 | 0.186383897 |
| homeostatic | 9dpa | 287.3919295 | 288.767395 | 288.0796622 | 0.010631732 |

| | | | | | |
|---|---|---|---|---|---|
| homeostatic | 9dpa | 39.42867172 | 39.22948714 | 39.32907943 | -0.019264913 |
| homeostatic | 9dpa | 265.2638447 | 261.7345592 | 263.499202 | -0.018804946 |
| homeostatic | 9dpa | 28.77898974 | 31.74264173 | 30.26081574 | 0.141200827 |
| homeostatic | 9dpa | 1903.169225 | 1914.40441 | 1908.786817 | 0.00949145 |
| homeostatic | 9dpa | 21.31404163 | 21.81257321 | 21.56330742 | 0.040751722 |
| homeostatic | 9dpa | 119.8823835 | 129.7259729 | 124.8041782 | 0.113745544 |
| homeostatic | 9dpa | 50.67613603 | 54.61626064 | 52.64619833 | 0.109358437 |
| homeostatic | 9dpa | 24.99725879 | 25.35792748 | 25.17759314 | 0.022132589 |
| homeostatic | 9dpa | 115.2196142 | 114.7239172 | 114.9717657 | -0.01343229 |
| homeostatic | 9dpa | 38.58474636 | 33.92072901 | 36.25273768 | -0.185809461 |
| homeostatic | 9dpa | 64.00602643 | 64.65070833 | 64.32836738 | 0.015551881 |
| homeostatic | 9dpa | 3964.781131 | 3952.475551 | 3958.628341 | -0.005456101 |
| homeostatic | 9dpa | 183.4965361 | 188.522472 | 186.009504 | 0.038797263 |
| homeostatic | 9dpa | 93.65307889 | 91.30644956 | 92.47976423 | -0.029798615 |
| homeostatic | 9dpa | 41.17371528 | 44.38627305 | 42.77999417 | 0.106941871 |
| homeostatic | 9dpa | 286.8518801 | 284.0317675 | 285.4418238 | -0.008264349 |
| homeostatic | 9dpa | 117.5191096 | 116.3624531 | 116.9407814 | -0.012263868 |
| homeostatic | 9dpa | 88.06168595 | 90.62945853 | 89.34557224 | 0.041817984 |
| homeostatic | 9dpa | 59.43581054 | 67.36232253 | 63.39906654 | 0.180903095 |
| homeostatic | 9dpa | 76.35755635 | 78.12620142 | 77.24187889 | 0.034728574 |
| homeostatic | 9dpa | 145.0038313 | 143.9910149 | 144.4974231 | -0.008230514 |
| homeostatic | 9dpa | 30.60350756 | 34.79526783 | 32.6993877 | 0.185044338 |
| homeostatic | 9dpa | 30.60350756 | 34.79526783 | 32.6993877 | 0.185044338 |
| homeostatic | 9dpa | 22.40465613 | 23.222331 | 22.81349357 | 0.041504934 |
| homeostatic | 9dpa | 452.9624557 | 451.0674479 | 452.0149518 | -0.00599296 |
| homeostatic | 9dpa | 12.40245462 | 14.46527253 | 13.43386357 | 0.220150707 |
| homeostatic | 9dpa | 393.4042724 | 386.7452448 | 390.0747586 | -0.023347515 |
| homeostatic | 9dpa | 152.2757242 | 153.7957062 | 153.0357152 | 0.012987003 |
| homeostatic | 9dpa | 31.15993497 | 36.26732146 | 33.71362822 | 0.219346632 |
| homeostatic | 9dpa | 100.647273 | 99.3890138 | 100.0181434 | -0.02230718 |
| homeostatic | 9dpa | 42.99248368 | 44.29299297 | 43.64273832 | 0.041054472 |
| homeostatic | 9dpa | 21.28201589 | 24.17269102 | 22.72735345 | 0.185548917 |
| homeostatic | 9dpa | 18.87016615 | 21.50614664 | 20.18815639 | 0.187976361 |
| homeostatic | 9dpa | 62.10296177 | 64.18679985 | 63.14488081 | 0.047537783 |
| homeostatic | 9dpa | 95.63835346 | 93.54539673 | 94.5918751 | -0.031169677 |
| homeostatic | 9dpa | 43.7503731 | 42.20863866 | 42.97950588 | -0.045797233 |
| homeostatic | 9dpa | 813.3437016 | 798.4013222 | 805.8725119 | -0.027282911 |
| homeostatic | 9dpa | 14.03088729 | 15.98096138 | 15.00592434 | 0.188240123 |
| homeostatic | 9dpa | 61.14907288 | 61.74267028 | 61.44587158 | 0.019283167 |
| homeostatic | 9dpa | 176.7124163 | 179.0818594 | 177.8971378 | 0.021766641 |
| homeostatic | 9dpa | 33.08720521 | 35.68938778 | 34.3882965 | 0.111080122 |
| homeostatic | 9dpa | 25.51260558 | 23.71557735 | 24.61409147 | -0.109306468 |
| homeostatic | 9dpa | 52.75156108 | 45.35835819 | 49.05495963 | -0.217634649 |
| homeostatic | 9dpa | 58.19229186 | 62.77652193 | 60.4844069 | 0.11007761 |
| homeostatic | 9dpa | 198.3201017 | 200.4347146 | 199.3774082 | 0.016497203 |

| | | | | | |
|---|---|---|---|---|---|
| homeostatic | 9dpa | 3118.632713 | 3141.541861 | 3130.087287 | 0.011064597 |
| homeostatic | 9dpa | 39.78226002 | 39.20256544 | 39.49241273 | -0.03548388 |
| homeostatic | 9dpa | 39.78226002 | 39.20256544 | 39.49241273 | -0.03548388 |
| homeostatic | 9dpa | 205.4217405 | 209.2850334 | 207.3533869 | 0.021942101 |
| homeostatic | 9dpa | 24.13266389 | 24.82652762 | 24.47959576 | 0.041704753 |
| homeostatic | 9dpa | 245.1838382 | 251.1503456 | 248.1670919 | 0.036122882 |
| homeostatic | 9dpa | 138.4880704 | 136.0653427 | 137.2767066 | -0.028443003 |
| homeostatic | 9dpa | 36.95651761 | 38.89404436 | 37.92528099 | 0.076074625 |
| homeostatic | 9dpa | 45.29343311 | 49.89995095 | 47.59669203 | 0.140245496 |
| homeostatic | 9dpa | 26.24678883 | 25.62937549 | 25.93808216 | -0.030019513 |
| homeostatic | 9dpa | 231.3109522 | 224.0282176 | 227.6695849 | -0.043839015 |
| homeostatic | 9dpa | 37.24345068 | 41.13000234 | 39.18672651 | 0.143202151 |
| homeostatic | 9dpa | 1031.532448 | 1037.635059 | 1034.583754 | 0.010544515 |
| homeostatic | 9dpa | 211.192874 | 209.5494397 | 210.3711569 | -0.016740295 |
| homeostatic | 9dpa | 200.3076631 | 197.874837 | 199.0912501 | -0.017119672 |
| homeostatic | 9dpa | 21.28926344 | 22.45102911 | 21.87014628 | 0.073118266 |
| homeostatic | 9dpa | 27.37903353 | 24.16836294 | 25.77369823 | -0.182364671 |
| homeostatic | 9dpa | 116.5430059 | 118.5930343 | 117.5680201 | 0.024831103 |
| homeostatic | 9dpa | 67.02311208 | 59.1061734 | 63.06464274 | -0.180361904 |
| homeostatic | 9dpa | 66.49450157 | 67.68400103 | 67.0892513 | 0.026795728 |
| homeostatic | 9dpa | 30.48501499 | 31.60210078 | 31.04355788 | 0.0438384 |
| homeostatic | 9dpa | 183.8967104 | 189.6243778 | 186.7605441 | 0.042593971 |
| homeostatic | 9dpa | 72.16410866 | 74.3467717 | 73.25544018 | 0.037890289 |
| homeostatic | 9dpa | 76.41279256 | 82.37077019 | 79.39178138 | 0.107464717 |
| homeostatic | 9dpa | 146.7526477 | 145.3717009 | 146.0621743 | -0.014587229 |
| homeostatic | 9dpa | 170.4198397 | 172.1186722 | 171.2692559 | 0.011056464 |
| homeostatic | 9dpa | 47.79045358 | 45.35018062 | 46.5703171 | -0.074917602 |
| homeostatic | 9dpa | 46.64351861 | 46.08848248 | 46.36600055 | -0.014461504 |
| homeostatic | 9dpa | 54.18409059 | 51.49071671 | 52.83740365 | -0.07399263 |
| homeostatic | 9dpa | 47.17332548 | 46.3509757 | 46.76215059 | -0.023124876 |
| homeostatic | 9dpa | 34.64858744 | 35.52254893 | 35.08556818 | 0.03759258 |
| homeostatic | 9dpa | 177.7522562 | 176.9176315 | 177.3349438 | -0.012684262 |
| homeostatic | 9dpa | 25.84552411 | 27.20854635 | 26.52703523 | 0.071265611 |
| homeostatic | 9dpa | 26.24390578 | 26.00020989 | 26.12205783 | -0.023332216 |
| homeostatic | 9dpa | 67.99685868 | 66.71486273 | 67.3558607 | -0.015250689 |
| homeostatic | 9dpa | 106.2859758 | 106.8083855 | 106.5471806 | 0.015473529 |
| homeostatic | 9dpa | 16.46877593 | 17.54053817 | 17.00465705 | 0.085850159 |
| homeostatic | 9dpa | 245.1768342 | 242.8559529 | 244.0163936 | -0.009662981 |
| homeostatic | 9dpa | 20.76667634 | 21.71386088 | 21.24026861 | 0.057205929 |
| homeostatic | 9dpa | 23.90447465 | 20.62588459 | 22.26517962 | -0.213311402 |
| homeostatic | 9dpa | 61.76638332 | 63.81186782 | 62.78912557 | 0.039569261 |
| homeostatic | 9dpa | 111.2490821 | 112.6426975 | 111.9458898 | 0.011748969 |
| homeostatic | 9dpa | 58.55003376 | 53.14352669 | 55.84678022 | -0.139689319 |
| homeostatic | 9dpa | 30.01520017 | 29.28242407 | 29.64881212 | -0.044135323 |
| homeostatic | 9dpa | 221.2199178 | 217.5347878 | 219.3773528 | -0.026930486 |

| | | | | | |
|---|---|---|---|---|---|
| homeostatic | 9dpa | 30.88532302 | 32.42445697 | 31.65489 | 0.068458767 |
| homeostatic | 9dpa | 4026.2594 | 4067.256572 | 4046.757986 | 0.014602725 |
| homeostatic | 9dpa | 28.29880907 | 29.78879957 | 29.04380432 | 0.07487163 |
| homeostatic | 9dpa | 30.71781223 | 31.13327887 | 30.92554555 | 0.026141887 |
| homeostatic | 9dpa | 85.81890429 | 86.72113136 | 86.27001782 | 0.020188746 |
| homeostatic | 9dpa | 40.38448952 | 37.38304485 | 38.88376718 | -0.10815646 |
| homeostatic | 9dpa | 53.82632163 | 52.19561196 | 53.0109668 | -0.042930709 |
| homeostatic | 9dpa | 22.41986908 | 21.38477663 | 21.90232285 | -0.068784604 |
| homeostatic | 9dpa | 346.4358266 | 349.1670878 | 347.8014572 | 0.008527756 |
| homeostatic | 9dpa | 217.220355 | 211.5785383 | 214.3994467 | -0.037970411 |
| homeostatic | 9dpa | 407.6931906 | 400.3888995 | 404.0410451 | -0.02684724 |
| homeostatic | 9dpa | 154.0865252 | 150.6292615 | 152.3578933 | -0.030607571 |
| homeostatic | 9dpa | 151.2606268 | 147.0334629 | 149.1470449 | -0.041241754 |
| homeostatic | 9dpa | 779.3405046 | 769.8517001 | 774.5961024 | -0.017494117 |
| homeostatic | 9dpa | 1329.179087 | 1321.139179 | 1325.159133 | -0.009129058 |
| homeostatic | 9dpa | 51.44658675 | 59.53403497 | 55.49031086 | 0.210323335 |
| homeostatic | 9dpa | 42.52360735 | 46.80216185 | 44.6628846 | 0.138136459 |
| homeostatic | 9dpa | 42.47210947 | 43.71219196 | 43.09215072 | 0.037276687 |
| homeostatic | 9dpa | 71.06074048 | 72.71363425 | 71.88718737 | 0.029980517 |
| homeostatic | 9dpa | 78.16283247 | 84.10879083 | 81.13581165 | 0.106347167 |
| homeostatic | 9dpa | 17.14808119 | 15.99192583 | 16.57000351 | -0.108047917 |
| homeostatic | 9dpa | 133.622348 | 115.5220685 | 124.5722082 | -0.209961193 |
| homeostatic | 9dpa | 18.79233156 | 21.7342133 | 20.26327243 | 0.210292979 |
| homeostatic | 9dpa | 21.51488672 | 19.57425162 | 20.54456917 | -0.135556135 |
| homeostatic | 9dpa | 44.74575002 | 43.38796446 | 44.06685724 | -0.042337174 |
| homeostatic | 9dpa | 19.22008175 | 16.99208523 | 18.10608349 | -0.178690855 |
| homeostatic | 9dpa | 28.63839521 | 33.149747 | 30.89407111 | 0.209898748 |
| homeostatic | 9dpa | 878.7827475 | 873.3287069 | 876.0557272 | -0.006286991 |
| homeostatic | 9dpa | 48.13777245 | 48.91581953 | 48.52679599 | 0.023857948 |
| homeostatic | 9dpa | 64.70831051 | 61.55009443 | 63.12920247 | -0.073400263 |
| homeostatic | 9dpa | 293.8090068 | 296.1364683 | 294.9727375 | 0.011615613 |
| homeostatic | 9dpa | 23.1935753 | 21.15207608 | 22.17282569 | -0.135217914 |
| homeostatic | 9dpa | 32.61247572 | 35.73636622 | 34.17442097 | 0.132807725 |
| homeostatic | 9dpa | 228.2200328 | 224.3370284 | 226.2785306 | -0.027238267 |
| homeostatic | 9dpa | 186.6952928 | 191.8937714 | 189.2945321 | 0.041640376 |
| homeostatic | 9dpa | 100.2627793 | 98.33598341 | 99.29938138 | -0.027203346 |
| homeostatic | 9dpa | 429.7952013 | 435.3113153 | 432.5532583 | 0.018169269 |
| homeostatic | 9dpa | 53.4381292 | 57.51315274 | 55.47564097 | 0.104533837 |
| homeostatic | 9dpa | 23.48843131 | 22.34685253 | 22.91764192 | -0.070171486 |
| homeostatic | 9dpa | 34.97900113 | 31.83163949 | 33.40532031 | -0.134382002 |
| homeostatic | 9dpa | 20.8725556 | 19.74978414 | 20.31116987 | -0.085440546 |
| homeostatic | 9dpa | 51.39116987 | 49.76982185 | 50.58049586 | -0.044460792 |
| homeostatic | 9dpa | 65.87307412 | 69.10738166 | 67.49022789 | 0.069830428 |
| homeostatic | 9dpa | 50.73310732 | 47.13412967 | 48.93361849 | -0.107901462 |
| homeostatic | 9dpa | 64.66411989 | 60.15806872 | 62.4110943 | -0.103486179 |

| | | | | | |
|---|---|---|---|---|---|
| homeostatic | 9dpa | 66.7716402 | 65.18446087 | 65.97805054 | -0.033836851 |
| homeostatic | 9dpa | 17.22286837 | 19.47805648 | 18.35046243 | 0.176766071 |
| homeostatic | 9dpa | 29.56602887 | 28.74264485 | 29.15433686 | -0.046100902 |
| homeostatic | 9dpa | 311.9974927 | 294.6170301 | 303.3072614 | -0.082353276 |
| homeostatic | 9dpa | 170.5488697 | 167.4595819 | 169.0042258 | -0.027846551 |
| homeostatic | 9dpa | 148.9934801 | 146.7785131 | 147.8859966 | -0.013892918 |
| homeostatic | 9dpa | 68.40847064 | 75.28093138 | 71.84470101 | 0.138118016 |
| homeostatic | 9dpa | 81.57343635 | 83.15514943 | 82.36429289 | 0.022898383 |
| homeostatic | 9dpa | 43.35736909 | 37.56239037 | 40.45987973 | -0.20670144 |
| homeostatic | 9dpa | 732.7618205 | 739.6344553 | 736.1981379 | 0.013059591 |
| homeostatic | 9dpa | 26.79148795 | 23.78414675 | 25.28781735 | -0.171890907 |
| homeostatic | 9dpa | 45.18294183 | 44.10040523 | 44.64167353 | -0.036681792 |
| homeostatic | 9dpa | 1091.019229 | 1095.097244 | 1093.058237 | 0.005452159 |
| homeostatic | 9dpa | 54.91219674 | 47.60880274 | 51.26049974 | -0.205507436 |
| homeostatic | 9dpa | 375.5624656 | 373.0655139 | 374.3139898 | -0.007460243 |
| homeostatic | 9dpa | 80.99423111 | 83.05047521 | 82.02235316 | 0.036288695 |
| homeostatic | 9dpa | 91388.06941 | 90580.20167 | 90984.13554 | -0.012801049 |
| homeostatic | 9dpa | 81.66819885 | 72.54086622 | 77.10453254 | -0.170663741 |
| homeostatic | 9dpa | 814.8066271 | 819.7959758 | 817.3013014 | 0.009549903 |
| homeostatic | 9dpa | 208.4711262 | 205.0432266 | 206.7571764 | -0.025874809 |
| homeostatic | 9dpa | 140.3197704 | 141.8414141 | 141.0805922 | 0.018472592 |
| homeostatic | 9dpa | 15.25338798 | 13.21772872 | 14.23555835 | -0.205221561 |
| homeostatic | 9dpa | 104.9045662 | 107.0289325 | 105.9667494 | 0.028398873 |
| homeostatic | 9dpa | 25.20363088 | 21.8766124 | 23.54012164 | -0.204701817 |
| homeostatic | 9dpa | 49.25479544 | 50.1260628 | 49.69042912 | 0.019520121 |
| homeostatic | 9dpa | 94.00443682 | 96.35468719 | 95.17956201 | 0.034809755 |
| homeostatic | 9dpa | 59.74843146 | 61.92068211 | 60.83455679 | 0.044331635 |
| homeostatic | 9dpa | 130.1223824 | 121.2348242 | 125.6786033 | -0.1021521 |
| homeostatic | 9dpa | 30.89338696 | 26.81955524 | 28.8564711 | -0.204003206 |
| homeostatic | 9dpa | 38.53312462 | 36.75775489 | 37.64543976 | -0.067851093 |
| homeostatic | 9dpa | 66.05449001 | 64.37794353 | 65.21621677 | -0.040100923 |
| homeostatic | 9dpa | 598.7980181 | 592.9712594 | 595.8846388 | -0.012734424 |
| homeostatic | 9dpa | 116.4605567 | 122.8351961 | 119.6478764 | 0.076469045 |
| homeostatic | 9dpa | 42.10259299 | 41.15140564 | 41.62699931 | -0.0338782 |
| homeostatic | 9dpa | 796.4685544 | 790.4006574 | 793.4346059 | -0.012148401 |
| homeostatic | 9dpa | 110.4873392 | 109.529614 | 110.0084766 | -0.019391809 |
| homeostatic | 9dpa | 120.4146155 | 122.4707098 | 121.4426626 | 0.012116314 |
| homeostatic | 9dpa | 335.5559535 | 334.3924078 | 334.9741807 | -0.005015682 |
| homeostatic | 9dpa | 337.8344865 | 332.3146867 | 335.0745866 | -0.020816408 |
| homeostatic | 9dpa | 481.3048578 | 481.0752024 | 481.1900301 | -0.004673804 |
| homeostatic | 9dpa | 108.4089797 | 111.8595162 | 110.134248 | 0.043960485 |
| homeostatic | 9dpa | 37.1368085 | 37.94178528 | 37.53929689 | 0.040035389 |
| homeostatic | 9dpa | 345.1422906 | 340.5396605 | 342.8409755 | -0.018659394 |
| homeostatic | 9dpa | 24.49271334 | 21.77118988 | 23.13195161 | -0.169797381 |
| homeostatic | 9dpa | 66.43647074 | 60.58640192 | 63.51143633 | -0.133465806 |

| | | | | | |
|---|---|---|---|---|---|
| homeostatic | 9dpa | 11.02058998 | 12.69045085 | 11.85552042 | 0.202466648 |
| homeostatic | 9dpa | 27.13832795 | 24.13027691 | 25.63430243 | -0.167425113 |
| homeostatic | 9dpa | 41.74991095 | 43.51576188 | 42.63283642 | 0.063915538 |
| homeostatic | 9dpa | 17.7317264 | 19.97871055 | 18.85521848 | 0.170012575 |
| homeostatic | 9dpa | 36.78679721 | 34.39270042 | 35.58974881 | -0.098194217 |
| homeostatic | 9dpa | 22.9918795 | 22.43143465 | 22.71165707 | -0.048819395 |
| homeostatic | 9dpa | 684.9847262 | 692.2368513 | 688.6107887 | 0.014651391 |
| homeostatic | 9dpa | 32.94520621 | 33.63360228 | 33.28940424 | 0.02564067 |
| homeostatic | 9dpa | 24.72320649 | 21.49797185 | 23.11058917 | -0.201162289 |
| homeostatic | 9dpa | 1618.835709 | 1599.694489 | 1609.265099 | -0.017748855 |
| homeostatic | 9dpa | 171.8499099 | 172.089437 | 171.9696734 | 0.006737575 |
| homeostatic | 9dpa | 17.99623907 | 20.20126 | 19.09874954 | 0.166966851 |
| homeostatic | 9dpa | 101.3858855 | 102.8060652 | 102.0959754 | 0.012850674 |
| homeostatic | 9dpa | 213.9143801 | 211.2600507 | 212.5872154 | -0.019542102 |
| homeostatic | 9dpa | 35.55788662 | 33.21696143 | 34.38742402 | -0.101626541 |
| homeostatic | 9dpa | 15.56413868 | 13.79954638 | 14.68184253 | -0.17284088 |
| homeostatic | 9dpa | 182.0233488 | 177.2957273 | 179.659538 | -0.038513709 |
| homeostatic | 9dpa | 35.84996703 | 36.37502088 | 36.11249395 | 0.017174147 |
| homeostatic | 9dpa | 37.41569945 | 32.55947525 | 34.98758735 | -0.199892512 |
| homeostatic | 9dpa | 50.21201635 | 50.72193242 | 50.46697438 | 0.020116026 |
| homeostatic | 9dpa | 27222.58378 | 27387.77531 | 27305.17955 | 0.008803968 |
| homeostatic | 9dpa | 22.34994035 | 20.90555452 | 21.62774744 | -0.095392583 |
| homeostatic | 9dpa | 216.3220862 | 218.6563531 | 217.4892196 | 0.016435049 |
| homeostatic | 9dpa | 31.06633044 | 29.00713891 | 30.03673467 | -0.098232999 |
| homeostatic | 9dpa | 71.51843759 | 80.30820794 | 75.91332277 | 0.167128322 |
| homeostatic | 9dpa | 20.52042491 | 17.87970349 | 19.2000642 | -0.198715569 |
| homeostatic | 9dpa | 46.84511462 | 45.54030083 | 46.19270773 | -0.037013054 |
| homeostatic | 9dpa | 38.44048678 | 37.39963031 | 37.92005854 | -0.023412248 |
| homeostatic | 9dpa | 34.66679087 | 30.87313409 | 32.76996248 | -0.166822305 |
| homeostatic | 9dpa | 39.65408882 | 37.83800262 | 38.74604572 | -0.065904866 |
| homeostatic | 9dpa | 1766.740171 | 1780.238133 | 1773.489152 | 0.01170631 |
| homeostatic | 9dpa | 94.90742463 | 99.6445445 | 97.27598456 | 0.070276801 |
| homeostatic | 9dpa | 404.8220466 | 403.0155541 | 403.9188003 | -0.008835322 |
| homeostatic | 9dpa | 85.9400825 | 87.03631075 | 86.48819662 | 0.020617524 |
| homeostatic | 9dpa | 123.9476785 | 121.8593561 | 122.9035173 | -0.028023697 |
| homeostatic | 9dpa | 96.499894 | 95.40601245 | 95.95295323 | -0.02029991 |
| homeostatic | 9dpa | 45.68036088 | 41.83080142 | 43.75558115 | -0.127863348 |
| homeostatic | 9dpa | 178.9562555 | 178.4087899 | 178.6825227 | -0.012148923 |
| homeostatic | 9dpa | 14.29071854 | 16.08137712 | 15.18604783 | 0.170487436 |
| homeostatic | 9dpa | 5364.535461 | 5381.476653 | 5373.006057 | 0.004430339 |
| homeostatic | 9dpa | 32.38702052 | 35.35759775 | 33.87230913 | 0.127989793 |
| homeostatic | 9dpa | 32.51680294 | 31.95942763 | 32.23811528 | -0.031755321 |
| homeostatic | 9dpa | 1060.89897 | 1055.438834 | 1058.168902 | -0.006371581 |
| homeostatic | 9dpa | 30.27838568 | 28.37167225 | 29.32502896 | -0.091662611 |
| homeostatic | 9dpa | 119.3066847 | 111.4386408 | 115.3726627 | -0.098282925 |

| | | | | | |
|---|---|---|---|---|---|
| homeostatic | 9dpa | 55.85835055 | 54.27409802 | 55.06622429 | -0.034512798 |
| homeostatic | 9dpa | 52.82661516 | 59.18089659 | 56.00375588 | 0.163688804 |
| homeostatic | 9dpa | 600.1744521 | 589.7061246 | 594.9402884 | -0.026420697 |
| homeostatic | 9dpa | 61.52373252 | 65.09248941 | 63.30811097 | 0.079074369 |
| homeostatic | 9dpa | 20.66298743 | 19.30013843 | 19.98156293 | -0.097366039 |
| homeostatic | 9dpa | 35382.14201 | 35482.84227 | 35432.49214 | 0.00410835 |
| homeostatic | 9dpa | 18.06022179 | 20.24136797 | 19.15079488 | 0.163897821 |
| homeostatic | 9dpa | 59.18404972 | 57.42442075 | 58.30423523 | -0.045354307 |
| homeostatic | 9dpa | 294.2022544 | 297.4518053 | 295.8270298 | 0.01636789 |
| homeostatic | 9dpa | 75.51346156 | 76.99890382 | 76.25618269 | 0.025362205 |
| homeostatic | 9dpa | 121.5809104 | 123.9999778 | 122.7904441 | 0.023378114 |
| homeostatic | 9dpa | 113.0589903 | 109.8062543 | 111.4326223 | -0.043959255 |
| homeostatic | 9dpa | 29.88362131 | 30.61005016 | 30.24683573 | 0.025785542 |
| homeostatic | 9dpa | 77.31378007 | 75.60545067 | 76.45961537 | -0.03339843 |
| homeostatic | 9dpa | 1359.454477 | 1354.750567 | 1357.102522 | -0.005141879 |
| homeostatic | 9dpa | 59.71295167 | 60.30768102 | 60.01031635 | 0.01959164 |
| homeostatic | 9dpa | 54.34654024 | 55.25544701 | 54.80099362 | 0.032428317 |
| homeostatic | 9dpa | 39.54573274 | 39.11145376 | 39.32859325 | -0.020097753 |
| homeostatic | 9dpa | 142.3930476 | 143.9069718 | 143.1500097 | 0.01454764 |
| homeostatic | 9dpa | 17.52746342 | 19.63038756 | 18.57892549 | 0.164848072 |
| homeostatic | 9dpa | 132.2984598 | 138.6466217 | 135.4725407 | 0.06809815 |
| homeostatic | 9dpa | 33.31758755 | 36.51090489 | 34.91424622 | 0.129819565 |
| homeostatic | 9dpa | 46.86159409 | 45.55674495 | 46.20916952 | -0.03123803 |
| homeostatic | 9dpa | 100.1528608 | 101.9042968 | 101.0285788 | 0.01483973 |
| homeostatic | 9dpa | 138.6617944 | 139.2472578 | 138.9545261 | 0.011075032 |
| homeostatic | 9dpa | 21.38418918 | 23.91080379 | 22.64749648 | 0.161330948 |
| homeostatic | 9dpa | 19.39292904 | 22.22092143 | 20.80692524 | 0.19431268 |
| homeostatic | 9dpa | 148.97998 | 148.0649487 | 148.5224644 | -0.007636222 |
| homeostatic | 9dpa | 256.2958239 | 252.0948687 | 254.1953463 | -0.024399365 |
| homeostatic | 9dpa | 3862.333427 | 3842.745567 | 3852.539497 | -0.007004971 |
| homeostatic | 9dpa | 67.57943818 | 66.13506196 | 66.85725007 | -0.037545526 |
| homeostatic | 9dpa | 28.5578393 | 25.53358692 | 27.04571311 | -0.161171295 |
| homeostatic | 9dpa | 182.2183656 | 180.2038717 | 181.2111186 | -0.016442486 |
| homeostatic | 9dpa | 30.5160764 | 29.55045396 | 30.03326518 | -0.03612881 |
| homeostatic | 9dpa | 68.07378675 | 68.208258 | 68.14102237 | -0.010396879 |
| homeostatic | 9dpa | 38.20409037 | 36.55745954 | 37.38077495 | -0.061009522 |
| homeostatic | 9dpa | 38.39698531 | 36.92794326 | 37.66246428 | -0.054074698 |
| homeostatic | 9dpa | 1911.635687 | 1916.711857 | 1914.173772 | 0.005049758 |
| homeostatic | 9dpa | 22538.30362 | 22430.51253 | 22484.40807 | -0.006794703 |
| homeostatic | 9dpa | 64.62907952 | 63.440442 | 64.03476076 | -0.014318767 |
| homeostatic | 9dpa | 54.25918945 | 56.6506256 | 55.45490752 | 0.06428978 |
| homeostatic | 9dpa | 66.82528798 | 65.64954723 | 66.23741761 | -0.021765627 |
| homeostatic | 9dpa | 18.82020878 | 20.52210223 | 19.67115551 | 0.124284165 |
| homeostatic | 9dpa | 18.82020878 | 20.52210223 | 19.67115551 | 0.124284165 |
| homeostatic | 9dpa | 39.99445432 | 37.41004098 | 38.70224765 | -0.096186636 |

| | | | | | |
|---|---|---|---|---|---|
| homeostatic | 9dpa | 82.76256905 | 77.31051458 | 80.03654182 | -0.098175677 |
| homeostatic | 9dpa | 27.82819099 | 26.48764825 | 27.15791962 | -0.069152029 |
| homeostatic | 9dpa | 99.82301721 | 98.65696667 | 99.23999194 | -0.012742566 |
| homeostatic | 9dpa | 79.35227462 | 74.1227307 | 76.73750266 | -0.098084246 |
| homeostatic | 9dpa | 81.04939509 | 82.29949955 | 81.67444732 | 0.01423941 |
| homeostatic | 9dpa | 44.73876446 | 41.71778618 | 43.22827532 | -0.099259846 |
| homeostatic | 9dpa | 63.25563335 | 64.43428982 | 63.84496158 | 0.020704711 |
| homeostatic | 9dpa | 29.26801341 | 27.45600078 | 28.36200709 | -0.09200788 |
| homeostatic | 9dpa | 29.76886645 | 26.0612147 | 27.91504057 | -0.190963096 |
| homeostatic | 9dpa | 155.3116581 | 153.7427491 | 154.5272036 | -0.012979215 |
| homeostatic | 9dpa | 13.24593108 | 11.81560711 | 12.5307691 | -0.164814349 |
| homeostatic | 9dpa | 24.67626482 | 24.07454678 | 24.3754058 | -0.025943514 |
| homeostatic | 9dpa | 6264.757769 | 6234.386283 | 6249.572026 | -0.007334622 |
| homeostatic | 9dpa | 86.49155538 | 85.90806421 | 86.19980979 | -0.010917624 |
| homeostatic | 9dpa | 1858.430234 | 1840.373361 | 1849.401798 | -0.013475621 |
| homeostatic | 9dpa | 63.05800158 | 59.84156767 | 61.44978463 | -0.076300119 |
| homeostatic | 9dpa | 35.9393839 | 35.22111571 | 35.5802498 | -0.020796754 |
| homeostatic | 9dpa | 84.75971062 | 86.55128061 | 85.65549561 | 0.030897373 |
| homeostatic | 9dpa | 175.9489721 | 173.1073449 | 174.5281585 | -0.017682275 |
| homeostatic | 9dpa | 28.63722206 | 30.55212208 | 29.59467207 | 0.094263579 |
| homeostatic | 9dpa | 1792.89139 | 1817.535674 | 1805.213532 | 0.01928255 |
| homeostatic | 9dpa | 134.1667881 | 143.6298929 | 138.8983405 | 0.097716267 |
| homeostatic | 9dpa | 120.0764522 | 121.2036411 | 120.6400466 | 0.020131305 |
| homeostatic | 9dpa | 103.7543 | 103.3430497 | 103.5486748 | -0.008324984 |
| homeostatic | 9dpa | 61.86321476 | 59.25261593 | 60.55791535 | -0.063253056 |
| homeostatic | 9dpa | 49.83845025 | 56.8412667 | 53.33985847 | 0.189064637 |
| homeostatic | 9dpa | 67.00688529 | 61.37082181 | 64.18885355 | -0.126709763 |
| homeostatic | 9dpa | 122.9050945 | 124.3261687 | 123.6156316 | 0.015436775 |
| homeostatic | 9dpa | 130.0180819 | 128.0686388 | 129.0433603 | -0.018182276 |
| homeostatic | 9dpa | 22.07822546 | 24.60779107 | 23.34300827 | 0.157046483 |
| homeostatic | 9dpa | 351.0992021 | 353.6518901 | 352.3755461 | 0.007456492 |
| homeostatic | 9dpa | 15.46280537 | 17.29171599 | 16.37726068 | 0.162868302 |
| homeostatic | 9dpa | 107.1396735 | 108.8682548 | 108.0039642 | 0.018860513 |
| homeostatic | 9dpa | 69.41989819 | 70.48057899 | 69.95023859 | 0.019621555 |
| homeostatic | 9dpa | 27.8916341 | 31.07428567 | 29.48295988 | 0.155497971 |
| homeostatic | 9dpa | 248.3331844 | 248.8783135 | 248.6057489 | 0.009108289 |
| homeostatic | 9dpa | 18.44876552 | 17.65969936 | 18.05423244 | -0.069628832 |
| homeostatic | 9dpa | 50.19717525 | 47.97677856 | 49.0869769 | -0.062155103 |
| homeostatic | 9dpa | 37.67518389 | 37.10023548 | 37.38770969 | -0.018968042 |
| homeostatic | 9dpa | 130.1512622 | 131.5547925 | 130.8530273 | 0.016003839 |
| homeostatic | 9dpa | 220.7491731 | 217.418173 | 219.0836731 | -0.016283751 |
| homeostatic | 9dpa | 107.8890436 | 106.3231485 | 107.106096 | -0.022097926 |
| homeostatic | 9dpa | 17.36343646 | 15.26163737 | 16.31253692 | -0.186981923 |
| homeostatic | 9dpa | 22.58214128 | 20.76377004 | 21.67295566 | -0.124947016 |
| homeostatic | 9dpa | 51.66941282 | 49.26080078 | 50.4651068 | -0.06992677 |

| | | | | | |
|---|---|---|---|---|---|
| homeostatic | 9dpa | 84.81116782 | 80.74036125 | 82.77576454 | -0.069182729 |
| homeostatic | 9dpa | 5409.273539 | 5459.520449 | 5434.396994 | 0.013420894 |
| homeostatic | 9dpa | 199.2672898 | 200.2596646 | 199.7634772 | 0.009984888 |
| homeostatic | 9dpa | 82.96767874 | 84.24759485 | 83.6076368 | 0.017205938 |
| homeostatic | 9dpa | 52.75717833 | 55.30345883 | 54.03031858 | 0.066184827 |
| homeostatic | 9dpa | 62.64475367 | 63.17273505 | 62.90874436 | 0.022580577 |
| homeostatic | 9dpa | 269.0079601 | 273.7771357 | 271.3925479 | 0.026332348 |
| homeostatic | 9dpa | 1025.091718 | 1019.420736 | 1022.256227 | -0.003735002 |
| homeostatic | 9dpa | 169.3230204 | 171.8691819 | 170.5961011 | 0.021702391 |
| homeostatic | 9dpa | 9541.208852 | 9601.508234 | 9571.358543 | 0.009277365 |
| homeostatic | 9dpa | 403.2763588 | 403.8046239 | 403.5404914 | 0.005510077 |
| homeostatic | 9dpa | 911.646238 | 917.4885286 | 914.5673833 | 0.010337314 |
| homeostatic | 9dpa | 25.1880245 | 22.63454549 | 23.911285 | -0.153142959 |
| homeostatic | 9dpa | 112.7153384 | 118.3147554 | 115.5150469 | 0.068961968 |
| homeostatic | 9dpa | 129.3930384 | 125.8539919 | 127.6235152 | -0.038432631 |
| homeostatic | 9dpa | 77.25693853 | 78.69076189 | 77.97385021 | 0.028117794 |
| homeostatic | 9dpa | 147.7203301 | 149.9424338 | 148.8313819 | 0.023979464 |
| homeostatic | 9dpa | 24.98063315 | 26.18931814 | 25.58497565 | 0.064942582 |
| homeostatic | 9dpa | 28.88638149 | 29.24698692 | 29.0666842 | 0.024163512 |
| homeostatic | 9dpa | 59.93373463 | 60.41485463 | 60.17429463 | 0.012618442 |
| homeostatic | 9dpa | 83.90986751 | 85.44692998 | 84.67839874 | 0.02033549 |
| homeostatic | 9dpa | 27.12082487 | 24.36651836 | 25.74367161 | -0.152472666 |
| homeostatic | 9dpa | 29.95114586 | 26.88162124 | 28.41638355 | -0.153724194 |
| homeostatic | 9dpa | 35.16001185 | 34.25944097 | 34.70972641 | -0.032385164 |
| homeostatic | 9dpa | 1542.332524 | 1533.999365 | 1538.165945 | -0.007568873 |
| homeostatic | 9dpa | 82.00379778 | 80.25249544 | 81.12814661 | -0.033292166 |
| homeostatic | 9dpa | 3162.588818 | 3185.676856 | 3174.132837 | 0.010959404 |
| homeostatic | 9dpa | 76.87162937 | 72.1138673 | 74.49274834 | -0.092100771 |
| homeostatic | 9dpa | 170.2408814 | 168.5070866 | 169.373984 | -0.015800579 |
| homeostatic | 9dpa | 42.77881122 | 46.46900625 | 44.62390873 | 0.12076219 |
| homeostatic | 9dpa | 48.81916788 | 44.90586931 | 46.8625186 | -0.121270032 |
| homeostatic | 9dpa | 29.59853584 | 31.58551179 | 30.59202381 | 0.092316189 |
| homeostatic | 9dpa | 28.36195204 | 27.16254308 | 27.76224756 | -0.060472776 |
| homeostatic | 9dpa | 41.10820052 | 42.14955114 | 41.62887583 | 0.019445443 |
| homeostatic | 9dpa | 20.03138677 | 17.64181678 | 18.83660177 | -0.1829211 |
| homeostatic | 9dpa | 34.05108858 | 32.47039234 | 33.26074046 | -0.06257624 |
| homeostatic | 9dpa | 20.1858769 | 22.87442304 | 21.53014997 | 0.182475373 |
| homeostatic | 9dpa | 42.57081624 | 43.54114527 | 43.05598075 | 0.024463144 |
| homeostatic | 9dpa | 22.2983381 | 24.81593773 | 23.55713792 | 0.152717419 |
| homeostatic | 9dpa | 79.95558493 | 75.01106291 | 77.48332392 | -0.091499799 |
| homeostatic | 9dpa | 200.9756242 | 198.906102 | 199.9408631 | -0.008475555 |
| homeostatic | 9dpa | 17.09123805 | 19.00830829 | 18.04977317 | 0.154536143 |
| homeostatic | 9dpa | 91.77816417 | 104.0791364 | 97.92865029 | 0.18143393 |
| homeostatic | 9dpa | 1673.731783 | 1662.405505 | 1668.068644 | -0.009349763 |
| homeostatic | 9dpa | 18.86287573 | 21.00366554 | 19.93327064 | 0.153211357 |

| | | | | | |
|---|---|---|---|---|---|
| homeostatic | 9dpa | 16.68693894 | 18.92236102 | 17.80464998 | 0.181105116 |
| homeostatic | 9dpa | 97.90232244 | 91.85344375 | 94.8778831 | -0.091701731 |
| homeostatic | 9dpa | 60.58665926 | 63.45831953 | 62.0224894 | 0.065107275 |
| homeostatic | 9dpa | 19.09486536 | 17.16009418 | 18.12747977 | -0.153230116 |
| homeostatic | 9dpa | 636.5305721 | 640.68326 | 638.6069161 | 0.00821395 |
| homeostatic | 9dpa | 30.5264562 | 28.07521005 | 29.30083312 | -0.11922575 |
| homeostatic | 9dpa | 24.05426642 | 22.59258632 | 23.32342637 | -0.091356555 |
| homeostatic | 9dpa | 227.5463353 | 224.4889045 | 226.0176199 | -0.017260762 |
| homeostatic | 9dpa | 78.75483469 | 76.6832738 | 77.71905424 | -0.040302491 |
| homeostatic | 9dpa | 29.15976848 | 31.580216 | 30.36999224 | 0.116609332 |
| homeostatic | 9dpa | 15.16410093 | 13.35732732 | 14.26071413 | -0.180073293 |
| homeostatic | 9dpa | 445.8955561 | 483.5042015 | 464.6998788 | 0.116901759 |
| homeostatic | 9dpa | 839.472359 | 846.6744941 | 843.0734266 | 0.012931104 |
| homeostatic | 9dpa | 463.49443 | 467.45441 | 465.47442 | 0.011846627 |
| homeostatic | 9dpa | 32.33533395 | 35.89297411 | 34.11415403 | 0.15000974 |
| homeostatic | 9dpa | 32.33533395 | 35.89297411 | 34.11415403 | 0.15000974 |
| homeostatic | 9dpa | 32.33533395 | 35.89297411 | 34.11415403 | 0.15000974 |
| homeostatic | 9dpa | 32.33533395 | 35.89297411 | 34.11415403 | 0.15000974 |
| homeostatic | 9dpa | 32.33533395 | 35.89297411 | 34.11415403 | 0.15000974 |
| homeostatic | 9dpa | 1242.328657 | 1239.102887 | 1240.715772 | -0.004287031 |
| homeostatic | 9dpa | 392.4050971 | 389.2785343 | 390.8418157 | -0.007493157 |
| homeostatic | 9dpa | 47.50331394 | 43.79896313 | 45.65113854 | -0.117497856 |
| homeostatic | 9dpa | 222.4955757 | 213.0609109 | 217.7782433 | -0.062366941 |
| homeostatic | 9dpa | 464.1040017 | 460.1808756 | 462.1424386 | -0.010461678 |
| homeostatic | 9dpa | 24.65700016 | 27.91899188 | 26.28799602 | 0.1787531 |
| homeostatic | 9dpa | 22.23503906 | 23.18057817 | 22.70780862 | 0.059398862 |
| homeostatic | 9dpa | 97.45637824 | 102.1024988 | 99.7794385 | 0.065227435 |
| homeostatic | 9dpa | 62.08950483 | 63.52534479 | 62.80742481 | 0.031936953 |
| homeostatic | 9dpa | 15.53072231 | 17.5588601 | 16.5447912 | 0.178736234 |
| homeostatic | 9dpa | 121.7365067 | 134.9169592 | 128.326733 | 0.148446426 |
| homeostatic | 9dpa | 23.78347159 | 24.47637478 | 24.12992319 | 0.038568274 |
| homeostatic | 9dpa | 30.45331357 | 33.05473439 | 31.75402398 | 0.116401473 |
| homeostatic | 9dpa | 64.52866321 | 66.01910373 | 65.27388347 | 0.022333059 |
| homeostatic | 9dpa | 55.14511742 | 54.16241528 | 54.65376635 | -0.025395931 |
| homeostatic | 9dpa | 361.5108694 | 353.3805239 | 357.4456967 | -0.032648675 |
| homeostatic | 9dpa | 113.9616433 | 115.1101891 | 114.5359162 | 0.018133321 |
| homeostatic | 9dpa | 118.0242087 | 115.9697995 | 116.9970041 | -0.026854505 |
| homeostatic | 9dpa | 301.5726464 | 300.2977278 | 300.9351871 | -0.006496011 |
| homeostatic | 9dpa | 119.1027914 | 117.0932241 | 118.0980078 | -0.028602442 |
| homeostatic | 9dpa | 35.28681297 | 36.02081707 | 35.65381502 | 0.02478715 |
| homeostatic | 9dpa | 55.30591581 | 54.4955208 | 54.9007183 | -0.020871858 |
| homeostatic | 9dpa | 32.73873702 | 36.28254828 | 34.51064265 | 0.148477167 |
| homeostatic | 9dpa | 45.37674901 | 45.11685329 | 45.24680115 | -0.0173244 |
| homeostatic | 9dpa | 1508.626722 | 1517.238668 | 1512.932695 | 0.008540518 |
| homeostatic | 9dpa | 66.68090953 | 72.33986718 | 69.51038836 | 0.116679254 |

| | | | | | |
|---|---|---|---|---|---|
| homeostatic | 9dpa | 15.887808 | 16.81525639 | 16.35153219 | 0.08292333 |
| homeostatic | 9dpa | 71.66432234 | 68.70934605 | 70.18683419 | -0.058259807 |
| homeostatic | 9dpa | 18.34239838 | 18.90403863 | 18.62321851 | 0.044711986 |
| homeostatic | 9dpa | 55.02235677 | 49.65922998 | 52.34079337 | -0.147957652 |
| homeostatic | 9dpa | 25.00845523 | 26.52792033 | 25.76818778 | 0.087629702 |
| homeostatic | 9dpa | 244.4642656 | 241.0076482 | 242.7359569 | -0.017148251 |
| homeostatic | 9dpa | 35.4200127 | 34.65185672 | 35.03593471 | -0.029363047 |
| homeostatic | 9dpa | 20.67792962 | 21.07642741 | 20.87717851 | 0.035815069 |
| homeostatic | 9dpa | 33.00278491 | 37.2314523 | 35.1171186 | 0.174504899 |
| homeostatic | 9dpa | 5394.861114 | 5367.8551 | 5381.358107 | -0.006882455 |
| homeostatic | 9dpa | 39.28199379 | 37.52620474 | 38.40409926 | -0.066280027 |
| homeostatic | 9dpa | 281.8141877 | 284.2039589 | 283.0090733 | 0.012608411 |
| homeostatic | 9dpa | 46.4000333 | 47.17196445 | 46.78599888 | 0.025740407 |
| homeostatic | 9dpa | 263.3404733 | 264.2523542 | 263.7964137 | 0.008475864 |
| homeostatic | 9dpa | 24.9109073 | 26.07581272 | 25.49336001 | 0.063853784 |
| homeostatic | 9dpa | 37.80013001 | 34.18250239 | 35.9913162 | -0.145672622 |
| homeostatic | 9dpa | 55.50489553 | 57.77771575 | 56.64130564 | 0.057864851 |
| homeostatic | 9dpa | 183.3627578 | 181.5120267 | 182.4373923 | -0.00799576 |
| homeostatic | 9dpa | 26.67884991 | 25.1234098 | 25.90112986 | -0.086547347 |
| homeostatic | 9dpa | 40.09216913 | 44.29788779 | 42.19502846 | 0.144317802 |
| homeostatic | 9dpa | 373.6996546 | 376.430518 | 375.0650863 | 0.007192555 |
| homeostatic | 9dpa | 226.4760122 | 223.4837421 | 224.9798772 | -0.018820324 |
| homeostatic | 9dpa | 44.90616273 | 44.63451862 | 44.77034068 | -0.013597438 |
| homeostatic | 9dpa | 131.7363415 | 129.4639171 | 130.6001293 | -0.021088788 |
| homeostatic | 9dpa | 26.76998791 | 29.57932407 | 28.17465599 | 0.143168538 |
| homeostatic | 9dpa | 36.93594963 | 37.43024796 | 37.18309879 | 0.026337067 |
| homeostatic | 9dpa | 28.16676052 | 29.72183691 | 28.94429872 | 0.079388457 |
| homeostatic | 9dpa | 236.3333373 | 254.5081817 | 245.4207595 | 0.107067482 |
| homeostatic | 9dpa | 424.5865073 | 421.9652074 | 423.2758574 | -0.009706958 |
| homeostatic | 9dpa | 256.2484211 | 254.3035816 | 255.2760014 | -0.006015123 |
| homeostatic | 9dpa | 53.91371817 | 54.04299281 | 53.97835549 | -0.010983455 |
| homeostatic | 9dpa | 30.21315185 | 27.31508325 | 28.76411755 | -0.143927513 |
| homeostatic | 9dpa | 22.08565593 | 23.94127645 | 23.01346619 | 0.115903231 |
| homeostatic | 9dpa | 223.1161088 | 232.8280735 | 227.9720911 | 0.062132966 |
| homeostatic | 9dpa | 124.1721027 | 129.4928855 | 126.8324941 | 0.059357015 |
| homeostatic | 9dpa | 74.8172799 | 71.19608436 | 73.00668213 | -0.070790609 |
| homeostatic | 9dpa | 42.53411148 | 41.514561 | 42.02433624 | -0.024662195 |
| homeostatic | 9dpa | 1591.393592 | 1569.900401 | 1580.646997 | -0.019985774 |
| homeostatic | 9dpa | 292.1366928 | 295.9511803 | 294.0439366 | 0.019269972 |
| homeostatic | 9dpa | 13.07895214 | 14.75536984 | 13.91716099 | 0.171394507 |
| homeostatic | 9dpa | 772.8332927 | 816.287453 | 794.5603728 | 0.078798429 |
| homeostatic | 9dpa | 772.8332927 | 816.287453 | 794.5603728 | 0.078798429 |
| homeostatic | 9dpa | 454.9791574 | 437.2342645 | 446.1067109 | -0.057937932 |
| homeostatic | 9dpa | 17.79376127 | 19.6257136 | 18.70973744 | 0.143862296 |
| homeostatic | 9dpa | 16.01044142 | 14.22624653 | 15.11834397 | -0.170935631 |

| | | | | | |
|---|---|---|---|---|---|
| homeostatic | 9dpa | 16.32087891 | 14.7607376 | 15.54080826 | -0.145304204 |
| homeostatic | 9dpa | 31.36718079 | 31.12460727 | 31.24589403 | -0.018247905 |
| homeostatic | 9dpa | 109.6745429 | 108.01596 | 108.8452515 | -0.020991347 |
| homeostatic | 9dpa | 12.99156231 | 14.64268515 | 13.81712373 | 0.170809822 |
| homeostatic | 9dpa | 242.0684514 | 244.6113512 | 243.3399013 | 0.00908225 |
| homeostatic | 9dpa | 23.192864 | 25.62247649 | 24.40767024 | 0.14265959 |
| homeostatic | 9dpa | 54.04717482 | 56.20604823 | 55.12661153 | 0.055621697 |
| homeostatic | 9dpa | 29.59647442 | 30.14467014 | 29.87057228 | 0.01431361 |
| homeostatic | 9dpa | 151.6834657 | 150.1046556 | 150.8940606 | -0.010246366 |
| homeostatic | 9dpa | 542.8237374 | 540.7933434 | 541.8085404 | -0.005792955 |
| homeostatic | 9dpa | 619.4607674 | 615.0110986 | 617.235933 | -0.009349426 |
| homeostatic | 9dpa | 14.43282457 | 16.19575938 | 15.31429197 | 0.169338147 |
| homeostatic | 9dpa | 20.58035391 | 19.99934697 | 20.28985044 | -0.037774972 |
| homeostatic | 9dpa | 102.724366 | 103.4713216 | 103.0978438 | 0.00907213 |
| homeostatic | 9dpa | 16.42045829 | 14.84708508 | 15.63377168 | -0.14290847 |
| homeostatic | 9dpa | 50.85089631 | 47.88475919 | 49.36782775 | -0.086169199 |
| homeostatic | 9dpa | 209.7679651 | 208.7254466 | 209.2467059 | -0.010159131 |
| homeostatic | 9dpa | 22.77541666 | 25.1633738 | 23.96939523 | 0.143011667 |
| homeostatic | 9dpa | 91.12660438 | 95.26351865 | 93.19506152 | 0.065641626 |
| homeostatic | 9dpa | 49.66085531 | 48.62712502 | 49.14399016 | -0.027133424 |
| homeostatic | 9dpa | 3396.799651 | 3405.90018 | 3401.349916 | 0.003790662 |
| homeostatic | 9dpa | 258.3100388 | 255.9988667 | 257.1544527 | -0.01269105 |
| homeostatic | 9dpa | 266.9995018 | 265.6721664 | 266.3358341 | -0.007998367 |
| homeostatic | 9dpa | 85.31977379 | 81.69296802 | 83.5063709 | -0.062123493 |
| homeostatic | 9dpa | 42.40841799 | 41.92241599 | 42.16541699 | -0.016080966 |
| homeostatic | 9dpa | 64.14618194 | 64.51074322 | 64.32846258 | 0.009403654 |
| homeostatic | 9dpa | 79.54250822 | 80.19058782 | 79.86654802 | 0.011123494 |
| homeostatic | 9dpa | 21.27890041 | 22.48006584 | 21.87948313 | 0.080690754 |
| homeostatic | 9dpa | 30.51662968 | 31.11979793 | 30.81821381 | 0.014640483 |
| homeostatic | 9dpa | 65.90365261 | 64.60470254 | 65.25417758 | -0.030430333 |
| homeostatic | 9dpa | 90.79299008 | 88.36328049 | 89.57813528 | -0.041725798 |
| homeostatic | 9dpa | 155.9782082 | 171.2117082 | 163.5949582 | 0.13445462 |
| homeostatic | 9dpa | 48.74732544 | 47.01919598 | 47.88326071 | -0.055055904 |
| homeostatic | 9dpa | 176.8674132 | 184.9023314 | 180.8848723 | 0.064291803 |
| homeostatic | 9dpa | 18.62688177 | 19.80808802 | 19.2174849 | 0.092591162 |
| homeostatic | 9dpa | 56.33734234 | 52.31764306 | 54.3274927 | -0.107134909 |
| homeostatic | 9dpa | 108.0636368 | 104.6704813 | 106.3670591 | -0.046754113 |
| homeostatic | 9dpa | 36.53848655 | 37.97237333 | 37.25542994 | 0.057125077 |
| homeostatic | 9dpa | 20.99925163 | 23.14737731 | 22.07331447 | 0.139784475 |
| homeostatic | 9dpa | 56.09133936 | 54.59019716 | 55.34076826 | -0.040368043 |
| homeostatic | 9dpa | 64.51016389 | 63.34007721 | 63.92512055 | -0.026158664 |
| homeostatic | 9dpa | 76.19026704 | 77.25381094 | 76.72203899 | 0.017127768 |
| homeostatic | 9dpa | 63.07818176 | 58.52865771 | 60.80341974 | -0.108438215 |
| homeostatic | 9dpa | 204.5105205 | 201.9429196 | 203.22672 | -0.014923902 |
| homeostatic | 9dpa | 23.53100282 | 25.84617257 | 24.6885877 | 0.136041715 |

| | | | | | |
|---|---|---|---|---|---|
| homeostatic | 9dpa | 123.7638957 | 125.1342938 | 124.4490948 | 0.009849841 |
| homeostatic | 9dpa | 17.44912959 | 15.52789301 | 16.4885113 | -0.165314959 |
| homeostatic | 9dpa | 56.47538982 | 57.11551168 | 56.79545075 | 0.013309176 |
| homeostatic | 9dpa | 61.11754284 | 65.81517475 | 63.46635879 | 0.107017278 |
| homeostatic | 9dpa | 144.0302129 | 149.7493745 | 146.8897937 | 0.055989423 |
| homeostatic | 9dpa | 25.9385607 | 24.85244313 | 25.39550192 | -0.059214271 |
| homeostatic | 9dpa | 85.92223037 | 87.48296722 | 86.70259879 | 0.022420932 |
| homeostatic | 9dpa | 46.63370468 | 48.62575845 | 47.62973157 | 0.060992881 |
| homeostatic | 9dpa | 148.1701547 | 150.1470286 | 149.1585917 | 0.017581865 |
| homeostatic | 9dpa | 24.44499279 | 26.82308991 | 25.63404135 | 0.135745302 |
| homeostatic | 9dpa | 21.96613192 | 22.69507479 | 22.33060335 | 0.042175999 |
| homeostatic | 9dpa | 45.7349047 | 46.78632004 | 46.26061237 | 0.029918507 |
| homeostatic | 9dpa | 26.91867233 | 24.51061311 | 25.71464272 | -0.137071286 |
| homeostatic | 9dpa | 132.510194 | 140.4453808 | 136.4777874 | 0.083959352 |
| homeostatic | 9dpa | 50.97454657 | 54.03532285 | 52.50493471 | 0.0822975 |
| homeostatic | 9dpa | 20.58781418 | 18.37640049 | 19.48210734 | -0.163671851 |
| homeostatic | 9dpa | 430.7767151 | 420.6358531 | 425.7062841 | -0.033238616 |
| homeostatic | 9dpa | 21.30538113 | 22.53341288 | 21.91939701 | 0.078071522 |
| homeostatic | 9dpa | 343.2670474 | 348.767467 | 346.0172572 | 0.021750614 |
| homeostatic | 9dpa | 136.6368832 | 134.6475056 | 135.6421944 | -0.017811866 |
| homeostatic | 9dpa | 225.2054215 | 223.0578181 | 224.1316198 | -0.015458711 |
| homeostatic | 9dpa | 703.4123486 | 699.8055382 | 701.6089434 | -0.005489238 |
| homeostatic | 9dpa | 82.11493939 | 85.49615867 | 83.80554903 | 0.057060215 |
| homeostatic | 9dpa | 673.6944916 | 670.0685624 | 671.881527 | -0.005632462 |
| homeostatic | 9dpa | 72.16665183 | 73.59161363 | 72.87913273 | 0.021216378 |
| homeostatic | 9dpa | 192.2030573 | 192.9558207 | 192.579439 | 0.009064284 |
| homeostatic | 9dpa | 8386.499759 | 8344.65243 | 8365.576095 | -0.007007752 |
| homeostatic | 9dpa | 104.0722065 | 105.3320932 | 104.7021499 | 0.016625014 |
| homeostatic | 9dpa | 25.438034 | 25.11000511 | 25.27401955 | -0.023282285 |
| homeostatic | 9dpa | 136.5795831 | 135.2611766 | 135.9203799 | -0.008837844 |
| homeostatic | 9dpa | 294.6448639 | 298.2346501 | 296.439757 | 0.018388265 |
| homeostatic | 9dpa | 16650.43133 | 16732.30984 | 16691.37058 | 0.007024498 |
| homeostatic | 9dpa | 40.57136764 | 45.35835819 | 42.96486292 | 0.160903232 |
| homeostatic | 9dpa | 106.9487524 | 105.2793366 | 106.1140445 | -0.020742328 |
| homeostatic | 9dpa | 171.9378444 | 174.5807142 | 173.2592793 | 0.019557586 |
| homeostatic | 9dpa | 129.8119855 | 131.909692 | 130.8608387 | 0.01615564 |
| homeostatic | 9dpa | 69.3301318 | 70.13651084 | 69.73332132 | 0.020181313 |
| homeostatic | 9dpa | 28093.71464 | 28158.56086 | 28126.13775 | 0.003407806 |
| homeostatic | 9dpa | 126.9891764 | 124.7440038 | 125.8665901 | -0.026538645 |
| homeostatic | 9dpa | 27.37130381 | 25.4734725 | 26.42238815 | -0.102285364 |
| homeostatic | 9dpa | 251.5258784 | 252.1907041 | 251.8582913 | 0.006712761 |
| homeostatic | 9dpa | 15.14293957 | 16.65201134 | 15.89747545 | 0.137281136 |
| homeostatic | 9dpa | 78.04706269 | 79.92066594 | 78.98386432 | 0.034303085 |
| homeostatic | 9dpa | 415.9580621 | 412.1973258 | 414.077694 | -0.011898757 |
| homeostatic | 9dpa | 1003.335783 | 1006.739328 | 1005.037555 | 0.006157497 |

| | | | | | |
|---|---|---|---|---|---|
| homeostatic | 9dpa | 76.16627651 | 75.12391282 | 75.64509466 | -0.008632703 |
| homeostatic | 9dpa | 71.59517232 | 72.22352449 | 71.9093484 | 0.013560934 |
| homeostatic | 9dpa | 409.0505613 | 405.8166543 | 407.4336078 | -0.012215412 |
| homeostatic | 9dpa | 40.67038278 | 41.08901143 | 40.87969711 | 0.021588758 |
| homeostatic | 9dpa | 197.6964639 | 199.5409217 | 198.6186928 | 0.011949214 |
| homeostatic | 9dpa | 63.73458858 | 65.65314121 | 64.6938649 | 0.037539702 |
| homeostatic | 9dpa | 48.53226105 | 53.1309472 | 50.83160413 | 0.130601829 |
| homeostatic | 9dpa | 35.43380216 | 38.04374445 | 36.73877331 | 0.102088387 |
| homeostatic | 9dpa | 794.4371648 | 801.1717281 | 797.8044465 | 0.012696039 |
| homeostatic | 9dpa | 4355.039221 | 4370.663671 | 4362.851446 | 0.005456754 |
| homeostatic | 9dpa | 1420.668834 | 1428.482545 | 1424.575689 | 0.00874051 |
| homeostatic | 9dpa | 138.1712503 | 139.6535063 | 138.9123783 | 0.013434049 |
| homeostatic | 9dpa | 143.573544 | 142.8574681 | 143.215506 | -0.010907853 |
| homeostatic | 9dpa | 4191.763407 | 4211.241706 | 4201.502557 | 0.006077284 |
| homeostatic | 9dpa | 90.71524888 | 93.01985339 | 91.86755113 | 0.032341696 |
| homeostatic | 9dpa | 85.40858098 | 87.48890452 | 86.44874275 | 0.031854142 |
| homeostatic | 9dpa | 14.85660512 | 13.50463408 | 14.1806196 | -0.135032942 |
| homeostatic | 9dpa | 44.46718349 | 43.68894385 | 44.07806367 | -0.023751477 |
| homeostatic | 9dpa | 450.9463638 | 456.9831844 | 453.9647741 | 0.020401616 |
| homeostatic | 9dpa | 30.14012414 | 30.62948082 | 30.38480248 | 0.025172226 |
| homeostatic | 9dpa | 23.66405696 | 22.67115304 | 23.167605 | -0.049896741 |
| homeostatic | 9dpa | 19.61842821 | 17.5924514 | 18.6054398 | -0.157642443 |
| homeostatic | 9dpa | 3132.681719 | 3120.655838 | 3126.668779 | -0.005688845 |
| homeostatic | 9dpa | 814.5479425 | 806.2424346 | 810.3951886 | -0.013763534 |
| homeostatic | 9dpa | 967.1089362 | 961.1790406 | 964.1439884 | -0.010139828 |
| homeostatic | 9dpa | 83.39077819 | 78.86095227 | 81.12586523 | -0.080784213 |
| homeostatic | 9dpa | 18.43787458 | 17.16152429 | 17.79969943 | -0.101341023 |
| homeostatic | 9dpa | 13.15307876 | 14.41779772 | 13.78543824 | 0.133514483 |
| homeostatic | 9dpa | 13.82899522 | 15.15464017 | 14.4918177 | 0.133644807 |
| homeostatic | 9dpa | 38.9182611 | 43.39494554 | 41.15660332 | 0.156448434 |
| homeostatic | 9dpa | 12.04518266 | 13.44632115 | 12.74575191 | 0.156614254 |
| homeostatic | 9dpa | 414.5408588 | 418.7910147 | 416.6659368 | 0.01206157 |
| homeostatic | 9dpa | 87.82022368 | 91.0013763 | 89.41079999 | 0.052746154 |
| homeostatic | 9dpa | 328.0986238 | 326.7804574 | 327.4395406 | -0.006448763 |
| homeostatic | 9dpa | 39.31510436 | 37.95639755 | 38.63575096 | -0.047893041 |
| homeostatic | 9dpa | 66.67455763 | 70.38045738 | 68.5275075 | 0.078241361 |
| homeostatic | 9dpa | 39.86458123 | 40.05996682 | 39.96227402 | 0.014590826 |
| homeostatic | 9dpa | 87.39858732 | 89.29093873 | 88.34476302 | 0.025455549 |
| homeostatic | 9dpa | 21.25023134 | 20.13133529 | 20.69078332 | -0.079365499 |
| homeostatic | 9dpa | 64.65523173 | 64.20404463 | 64.42963818 | -0.011051458 |
| homeostatic | 9dpa | 14.96956096 | 16.19156809 | 15.58056453 | 0.109528024 |
| homeostatic | 9dpa | 82.48047488 | 82.28035901 | 82.38041695 | -0.0132314 |
| homeostatic | 9dpa | 57.20307136 | 58.29271956 | 57.74789546 | 0.019339314 |
| homeostatic | 9dpa | 90.46390256 | 92.55146655 | 91.50768456 | 0.030434628 |
| homeostatic | 9dpa | 105.8310687 | 98.51276375 | 102.1719162 | -0.103048454 |

| | | | | | |
|---|---|---|---|---|---|
| homeostatic | 9dpa | 18.233331 | 17.49007625 | 17.86170363 | -0.059822983 |
| homeostatic | 9dpa | 59.75961799 | 60.87687001 | 60.318244 | 0.017064773 |
| homeostatic | 9dpa | 26.17351067 | 24.47461312 | 25.32406189 | -0.098412538 |
| homeostatic | 9dpa | 141.5440379 | 136.3078837 | 138.9259608 | -0.054812261 |
| homeostatic | 9dpa | 19.1635295 | 17.19755893 | 18.18054421 | -0.153945411 |
| homeostatic | 9dpa | 97.94562446 | 91.15994389 | 94.55278418 | -0.10321214 |
| homeostatic | 9dpa | 169.5240354 | 171.8366083 | 170.6803218 | 0.018349683 |
| homeostatic | 9dpa | 169.5240354 | 171.8366083 | 170.6803218 | 0.018349683 |
| homeostatic | 9dpa | 169.5240354 | 171.8366083 | 170.6803218 | 0.018349683 |
| homeostatic | 9dpa | 169.5240354 | 171.8366083 | 170.6803218 | 0.018349683 |
| homeostatic | 9dpa | 59.14820676 | 55.88021321 | 57.51420999 | -0.082731881 |
| homeostatic | 9dpa | 55.70849909 | 59.81159066 | 57.76004487 | 0.102468475 |
| homeostatic | 9dpa | 36.36544951 | 33.94455783 | 35.15500367 | -0.100538496 |
| homeostatic | 9dpa | 379.3739867 | 389.631301 | 384.5026439 | 0.038711368 |
| homeostatic | 9dpa | 2074.221814 | 2057.399575 | 2065.810694 | -0.011361066 |
| homeostatic | 9dpa | 473.902125 | 474.0355027 | 473.9688138 | 0.004398329 |
| homeostatic | 9dpa | 1213.983368 | 1219.941641 | 1216.962505 | 0.007185923 |
| homeostatic | 9dpa | 23.22989243 | 24.43370095 | 23.83179669 | 0.074272669 |
| homeostatic | 9dpa | 99.78111721 | 98.52830621 | 99.15471171 | -0.01701642 |
| homeostatic | 9dpa | 3894.008328 | 3871.798584 | 3882.903456 | -0.007955768 |
| homeostatic | 9dpa | 42.06270405 | 42.07037797 | 42.06654101 | -0.016690193 |
| homeostatic | 9dpa | 36.63125207 | 40.11125895 | 38.37125551 | 0.129882938 |
| homeostatic | 9dpa | 20.01795795 | 21.487317 | 20.75263748 | 0.10158823 |
| homeostatic | 9dpa | 51.69465771 | 53.04974478 | 52.37220125 | 0.035455329 |
| homeostatic | 9dpa | 29.25996678 | 30.04676365 | 29.65336521 | 0.037492302 |
| homeostatic | 9dpa | 7678.5627 | 7645.000951 | 7661.781826 | -0.00617398 |
| homeostatic | 9dpa | 35.79121854 | 35.81434947 | 35.802784 | 0.01276939 |
| homeostatic | 9dpa | 79.20777642 | 80.84112373 | 80.02445008 | 0.027713243 |
| homeostatic | 9dpa | 119.9456368 | 117.0928114 | 118.5192241 | -0.036378854 |
| homeostatic | 9dpa | 39.91219233 | 36.56840476 | 38.24029855 | -0.126163479 |
| homeostatic | 9dpa | 7275.802164 | 7244.135185 | 7259.968675 | -0.006100704 |
| homeostatic | 9dpa | 39.99839441 | 39.5254418 | 39.76191811 | -0.019582377 |
| homeostatic | 9dpa | 238.8075767 | 248.0096022 | 243.4085894 | 0.055006365 |
| homeostatic | 9dpa | 48.06631876 | 49.53654806 | 48.80143341 | 0.039603575 |
| homeostatic | 9dpa | 142.3246071 | 144.1780658 | 143.2513365 | 0.01903602 |
| homeostatic | 9dpa | 20.78417701 | 21.50602543 | 21.14510122 | 0.038572634 |
| homeostatic | 9dpa | 32.43674215 | 34.72331281 | 33.58002748 | 0.09783888 |
| homeostatic | 9dpa | 71.83169677 | 70.74937529 | 71.29053603 | -0.021895081 |
| homeostatic | 9dpa | 43.78707737 | 44.24130591 | 44.01419164 | 0.025810025 |
| homeostatic | 9dpa | 155.9362723 | 157.5077769 | 156.7220246 | 0.013198154 |
| homeostatic | 9dpa | 28.84708394 | 29.34049271 | 29.09378832 | 0.022547109 |
| homeostatic | 9dpa | 64.76264344 | 65.27481844 | 65.01873094 | 0.013233633 |
| homeostatic | 9dpa | 27.72235424 | 30.27580637 | 28.99908031 | 0.125827434 |
| homeostatic | 9dpa | 99.22375525 | 98.04103842 | 98.63239683 | -0.013770359 |
| homeostatic | 9dpa | 67.43072331 | 67.21771797 | 67.32422064 | 0.010785776 |

| | | | | | |
|---|---|---|---|---|---|
| homeostatic | 9dpa | 1055.54383 | 1050.94965 | 1053.24674 | -0.007461046 |
| homeostatic | 9dpa | 217.3651921 | 218.6731861 | 218.0191891 | 0.0107163 |
| homeostatic | 9dpa | 20.61122952 | 19.800164 | 20.20569676 | -0.054778391 |
| homeostatic | 9dpa | 634.2142279 | 633.261257 | 633.7377425 | -0.003713293 |
| homeostatic | 9dpa | 5058.533819 | 5041.325906 | 5049.929863 | -0.004722044 |
| homeostatic | 9dpa | 87.96190569 | 92.68528812 | 90.32359691 | 0.075739767 |
| homeostatic | 9dpa | 169.5573676 | 172.5291067 | 171.0432372 | 0.024354981 |
| homeostatic | 9dpa | 60.75674136 | 60.22908558 | 60.49291347 | -0.016265027 |
| homeostatic | 9dpa | 139.7891324 | 128.6138475 | 134.20149 | -0.120186396 |
| homeostatic | 9dpa | 132.9306062 | 131.2981818 | 132.114394 | -0.020358347 |
| homeostatic | 9dpa | 31.22375749 | 31.71297979 | 31.46836864 | 0.018188104 |
| homeostatic | 9dpa | 22.71305187 | 21.23008916 | 21.97157051 | -0.098176182 |
| homeostatic | 9dpa | 30.82170119 | 31.99791921 | 31.4098102 | 0.055304062 |
| homeostatic | 9dpa | 188.4696879 | 184.7815911 | 186.6256395 | -0.027273331 |
| homeostatic | 9dpa | 46.22984135 | 43.90453375 | 45.06718755 | -0.0741162 |
| homeostatic | 9dpa | 22.00628542 | 19.84428171 | 20.92528356 | -0.148865117 |
| homeostatic | 9dpa | 38.45349559 | 37.71578376 | 38.08463968 | -0.026782145 |
| homeostatic | 9dpa | 46.26082168 | 49.47753384 | 47.86917776 | 0.097317441 |
| homeostatic | 9dpa | 21.14424159 | 22.68375684 | 21.91399921 | 0.101134281 |
| homeostatic | 9dpa | 169.229563 | 162.8061395 | 166.0178512 | -0.056650951 |
| homeostatic | 9dpa | 27.95248798 | 27.61685596 | 27.78467197 | -0.022137905 |
| homeostatic | 9dpa | 2819.026353 | 2830.915837 | 2824.971095 | 0.006479255 |
| homeostatic | 9dpa | 27.34022002 | 25.07235672 | 26.20628837 | -0.123293612 |
| homeostatic | 9dpa | 25.05537764 | 27.29044517 | 26.17291141 | 0.122895938 |
| homeostatic | 9dpa | 38.73129631 | 38.21447583 | 38.47288607 | -0.01594561 |
| homeostatic | 9dpa | 18.33396444 | 16.53690142 | 17.43543293 | -0.148145416 |
| homeostatic | 9dpa | 21.97299934 | 19.86388352 | 20.91844143 | -0.148065694 |
| homeostatic | 9dpa | 77.98514622 | 71.50998069 | 74.74756345 | -0.12574269 |
| homeostatic | 9dpa | 29.62882384 | 30.46321133 | 30.04601759 | 0.017423203 |
| homeostatic | 9dpa | 59.79226453 | 66.24415346 | 63.018209 | 0.147721382 |
| homeostatic | 9dpa | 339.0843148 | 336.7804755 | 337.9323951 | -0.008337769 |
| homeostatic | 9dpa | 32.56526087 | 32.85768486 | 32.71147287 | 0.024297616 |
| homeostatic | 9dpa | 99.16748647 | 97.98438163 | 98.57593405 | -0.018819546 |
| homeostatic | 9dpa | 219.1293755 | 215.2944307 | 217.2119031 | -0.026225483 |
| homeostatic | 9dpa | 548.0424261 | 551.2987581 | 549.6705921 | 0.009430293 |
| homeostatic | 9dpa | 15.90458117 | 16.70634161 | 16.30546139 | 0.070721133 |
| homeostatic | 9dpa | 218.2509024 | 237.8870634 | 228.0689829 | 0.124396132 |
| homeostatic | 9dpa | 56.86935793 | 56.21654687 | 56.5429524 | -0.015319246 |
| homeostatic | 9dpa | 46.30014403 | 47.82215165 | 47.06114784 | 0.047618161 |
| homeostatic | 9dpa | 25.92712401 | 23.80331163 | 24.86521782 | -0.122302465 |
| homeostatic | 9dpa | 61.51406974 | 63.08261343 | 62.29834158 | 0.032765999 |
| homeostatic | 9dpa | 267.9018273 | 272.2247823 | 270.0633048 | 0.023920112 |
| homeostatic | 9dpa | 22.99596125 | 23.15670878 | 23.07633501 | 0.027100291 |
| homeostatic | 9dpa | 42.58093388 | 43.24326185 | 42.91209786 | 0.030819164 |
| homeostatic | 9dpa | 29.83082995 | 29.28229845 | 29.5565642 | -0.018328504 |

| | | | | | |
|---|---|---|---|---|---|
| homeostatic | 9dpa | 35.87347587 | 34.58168859 | 35.22758223 | -0.056667381 |
| homeostatic | 9dpa | 12.17282683 | 13.46576259 | 12.81929471 | 0.146014491 |
| homeostatic | 9dpa | 200.5196455 | 203.0091054 | 201.7643754 | 0.015073597 |
| homeostatic | 9dpa | 236.5793433 | 234.3386676 | 235.4590054 | -0.016412054 |
| homeostatic | 9dpa | 27.30367947 | 26.81863237 | 27.06115592 | -0.032385427 |
| homeostatic | 9dpa | 44.92890487 | 45.24207398 | 45.08548943 | 0.017469338 |
| homeostatic | 9dpa | 55.55630916 | 54.77555781 | 55.16593348 | -0.020881367 |
| homeostatic | 9dpa | 82.33399436 | 78.8346097 | 80.58430203 | -0.061224847 |
| homeostatic | 9dpa | 71.34498426 | 70.67993765 | 71.01246095 | -0.021307708 |
| homeostatic | 9dpa | 125.8113841 | 121.5886736 | 123.7000288 | -0.048201968 |
| homeostatic | 9dpa | 110.26229 | 116.1935424 | 113.2279162 | 0.075948543 |
| homeostatic | 9dpa | 40.86447779 | 41.28029951 | 41.07238865 | 0.020552886 |
| homeostatic | 9dpa | 67.84961756 | 70.2051286 | 69.02737308 | 0.051132312 |
| homeostatic | 9dpa | 17.58893564 | 15.90934896 | 16.7491423 | -0.145236493 |
| homeostatic | 9dpa | 18.50107624 | 17.0047092 | 17.75289272 | -0.12187182 |
| homeostatic | 9dpa | 813.6946098 | 818.5257349 | 816.1101723 | 0.009221177 |
| homeostatic | 9dpa | 164.7448248 | 159.2183409 | 161.9815828 | -0.049084573 |
| homeostatic | 9dpa | 4528.961862 | 4480.271665 | 4504.616763 | -0.015651311 |
| homeostatic | 9dpa | 123.8780273 | 128.7894509 | 126.3337391 | 0.054574652 |
| homeostatic | 9dpa | 23.30400511 | 25.37534496 | 24.33967503 | 0.121272344 |
| homeostatic | 9dpa | 961.9255633 | 972.8222766 | 967.37392 | 0.016706773 |
| homeostatic | 9dpa | 88.00448757 | 87.89171887 | 87.94810322 | 0.010795972 |
| homeostatic | 9dpa | 14.31490671 | 15.82817708 | 15.07154189 | 0.144620679 |
| homeostatic | 9dpa | 65.19069017 | 66.50045399 | 65.84557208 | 0.028983673 |
| homeostatic | 9dpa | 281.8457092 | 285.7289395 | 283.7873243 | 0.02031275 |
| homeostatic | 9dpa | 28.20082955 | 29.41390004 | 28.8073648 | 0.055446211 |
| homeostatic | 9dpa | 100.6191792 | 103.7048645 | 102.1620219 | 0.042751837 |
| homeostatic | 9dpa | 67.51530322 | 71.18589235 | 69.35059779 | 0.075472823 |
| homeostatic | 9dpa | 19.06062631 | 17.24562577 | 18.15312604 | -0.143985947 |
| homeostatic | 9dpa | 45.34982445 | 44.38058186 | 44.86520316 | -0.029453604 |
| homeostatic | 9dpa | 27.57737307 | 28.26762664 | 27.92249985 | 0.02556675 |
| homeostatic | 9dpa | 143.8355513 | 149.4962523 | 146.6659018 | 0.056093044 |
| homeostatic | 9dpa | 49.43917243 | 48.7014279 | 49.07030017 | -0.012435266 |
| homeostatic | 9dpa | 46.94610911 | 47.81839657 | 47.38225284 | 0.029600057 |
| homeostatic | 9dpa | 157.8177556 | 157.9691727 | 157.8934641 | -0.006118023 |
| homeostatic | 9dpa | 98.4274854 | 92.13218311 | 95.27983426 | -0.095863853 |
| homeostatic | 9dpa | 32.3240471 | 30.32306558 | 31.32355634 | -0.093564163 |
| homeostatic | 9dpa | 33.36067514 | 36.25789125 | 34.8092832 | 0.119025089 |
| homeostatic | 9dpa | 15.84763259 | 16.63508427 | 16.24135843 | 0.062122301 |
| homeostatic | 9dpa | 77.54989442 | 74.87147862 | 76.21068652 | -0.051713513 |
| homeostatic | 9dpa | 34.04642141 | 33.5759099 | 33.81116566 | -0.0195633 |
| homeostatic | 9dpa | 22.93171501 | 22.64592117 | 22.78881809 | -0.018256212 |
| homeostatic | 9dpa | 48.81782269 | 51.27096646 | 50.04439458 | 0.071325845 |
| homeostatic | 9dpa | 32.26598889 | 31.18812109 | 31.72705499 | -0.05210787 |
| homeostatic | 9dpa | 176.3730651 | 173.3948365 | 174.8839508 | -0.024822845 |

| | | | | | |
|---|---|---|---|---|---|
| homeostatic | 9dpa | 82.15985411 | 84.27692778 | 83.21839094 | 0.034128654 |
| homeostatic | 9dpa | 84.76665285 | 81.85542422 | 83.31103853 | -0.051159363 |
| homeostatic | 9dpa | 22.01986418 | 23.45499235 | 22.73742827 | 0.091979592 |
| homeostatic | 9dpa | 60.8914146 | 64.03786294 | 62.46463877 | 0.072799361 |
| homeostatic | 9dpa | 121.9308623 | 122.1869614 | 122.0589118 | 0.012281671 |
| homeostatic | 9dpa | 93.38179247 | 95.0692959 | 94.22554418 | 0.02178745 |
| homeostatic | 9dpa | 85.16392347 | 86.13574084 | 85.64983216 | 0.015850826 |
| homeostatic | 9dpa | 16.72083983 | 15.68161491 | 16.20122737 | -0.092773125 |
| homeostatic | 9dpa | 1478.368707 | 1473.12398 | 1475.746343 | -0.003227532 |
| homeostatic | 9dpa | 182.2337734 | 179.6333859 | 180.9335797 | -0.023906352 |
| homeostatic | 9dpa | 67.5839152 | 66.69329878 | 67.13860699 | -0.017711664 |
| homeostatic | 9dpa | 45.97018625 | 45.41928444 | 45.69473535 | -0.017174031 |
| homeostatic | 9dpa | 3889.044536 | 3897.937098 | 3893.490817 | 0.002637689 |
| homeostatic | 9dpa | 273.1289173 | 272.3670556 | 272.7479864 | -0.006189928 |
| homeostatic | 9dpa | 54.8850511 | 57.57459918 | 56.22982514 | 0.071032966 |
| homeostatic | 9dpa | 54.8850511 | 57.57459918 | 56.22982514 | 0.071032966 |
| homeostatic | 9dpa | 54.8850511 | 57.57459918 | 56.22982514 | 0.071032966 |
| homeostatic | 9dpa | 39.23451818 | 35.56487389 | 37.39969604 | -0.141026097 |
| homeostatic | 9dpa | 13.5502383 | 14.97431219 | 14.26227525 | 0.141303988 |
| homeostatic | 9dpa | 23.67327992 | 24.76480162 | 24.21904077 | 0.070635379 |
| homeostatic | 9dpa | 22.08070228 | 20.33617362 | 21.20843795 | -0.118600806 |
| homeostatic | 9dpa | 55.77165542 | 56.18561862 | 55.97863702 | 0.012123163 |
| homeostatic | 9dpa | 38.32491511 | 35.3242474 | 36.82458126 | -0.116751973 |
| homeostatic | 9dpa | 93.62340834 | 95.42110667 | 94.5222575 | 0.02894755 |
| homeostatic | 9dpa | 47.05192773 | 45.59679692 | 46.32436233 | -0.048080577 |
| homeostatic | 9dpa | 50.51863561 | 48.85517344 | 49.68690453 | -0.050483504 |
| homeostatic | 9dpa | 57.32953863 | 53.76790222 | 55.54872042 | -0.092444729 |
| homeostatic | 9dpa | 387.1264628 | 388.6022661 | 387.8643645 | 0.004320041 |
| homeostatic | 9dpa | 276.1468528 | 280.7782957 | 278.4625742 | 0.02493907 |
| homeostatic | 9dpa | 95.31288971 | 100.1204933 | 97.71669152 | 0.07089106 |
| homeostatic | 9dpa | 257.9148557 | 260.2905218 | 259.1026887 | 0.008852722 |
| homeostatic | 9dpa | 217.8595104 | 215.66019 | 216.7598502 | -0.013929848 |
| homeostatic | 9dpa | 193.3929236 | 200.2264102 | 196.8096669 | 0.049671505 |
| homeostatic | 9dpa | 139.5998835 | 137.8272768 | 138.7135802 | -0.019619751 |
| homeostatic | 9dpa | 54.38743886 | 57.09983862 | 55.74363874 | 0.070016818 |
| homeostatic | 9dpa | 100.2405192 | 97.92695631 | 99.08373777 | -0.033541164 |
| homeostatic | 9dpa | 80.35021124 | 81.38863175 | 80.8694215 | 0.015002006 |
| homeostatic | 9dpa | 27.19723098 | 29.94946402 | 28.5733475 | 0.139155868 |
| homeostatic | 9dpa | 37.31548198 | 36.80904614 | 37.06226406 | -0.01591786 |
| homeostatic | 9dpa | 14.83262135 | 13.89701306 | 14.3648172 | -0.098284851 |
| homeostatic | 9dpa | 329.9666328 | 327.289075 | 328.6278539 | -0.009481725 |
| homeostatic | 9dpa | 28.28810135 | 25.68074865 | 26.984425 | -0.138791648 |
| homeostatic | 9dpa | 827.8954501 | 824.4292325 | 826.1623413 | -0.006725532 |
| homeostatic | 9dpa | 98.87890155 | 89.84629298 | 94.36259727 | -0.138537919 |
| homeostatic | 9dpa | 35.11054938 | 31.8925956 | 33.50157249 | -0.138650764 |

| | | | | | |
| --- | --- | --- | --- | --- | --- |
| homeostatic | 9dpa | 59.14937519 | 58.62648752 | 58.88793136 | -0.00966557 |
| homeostatic | 9dpa | 133.9949663 | 135.6693622 | 134.8321642 | 0.02190122 |
| homeostatic | 9dpa | 70.7166831 | 73.29842122 | 72.00755216 | 0.050406669 |
| homeostatic | 9dpa | 73.39357012 | 73.08288857 | 73.23822935 | -0.014091602 |
| homeostatic | 9dpa | 105.7600712 | 104.965179 | 105.3626251 | -0.009603336 |
| homeostatic | 9dpa | 54.37461693 | 51.09763269 | 52.73612481 | -0.089807214 |
| homeostatic | 9dpa | 14984.32629 | 14904.87602 | 14944.60116 | -0.00757856 |
| homeostatic | 9dpa | 31.65521665 | 29.23626111 | 30.44573888 | -0.115565628 |
| homeostatic | 9dpa | 74.02133702 | 74.82168689 | 74.42151195 | 0.007984586 |
| homeostatic | 9dpa | 3641.863993 | 3624.460846 | 3633.162419 | -0.006453433 |
| homeostatic | 9dpa | 133.4285035 | 134.023762 | 133.7261327 | 0.010059904 |
| homeostatic | 9dpa | 399.7148857 | 397.2661224 | 398.490504 | -0.008022548 |
| homeostatic | 9dpa | 151.3643412 | 152.2663776 | 151.8153594 | 0.013114334 |
| homeostatic | 9dpa | 165.7840419 | 167.568408 | 166.676225 | 0.016732442 |
| homeostatic | 9dpa | 36.0673942 | 33.32343169 | 34.69541294 | -0.114079412 |
| homeostatic | 9dpa | 16.36936851 | 18.01073571 | 17.19005211 | 0.137511133 |
| homeostatic | 9dpa | 45.47046808 | 41.98907546 | 43.72977177 | -0.11515055 |
| homeostatic | 9dpa | 27.01152465 | 24.96634941 | 25.98893703 | -0.114070612 |
| homeostatic | 9dpa | 698.4766838 | 704.1837883 | 701.3302361 | 0.012759342 |
| homeostatic | 9dpa | 208.5388074 | 208.8334082 | 208.6861078 | -0.004095318 |
| homeostatic | 9dpa | 13.29275195 | 14.43352268 | 13.86313731 | 0.119026367 |
| homeostatic | 9dpa | 350.0578863 | 349.0858025 | 349.5718444 | -0.004581069 |
| homeostatic | 9dpa | 12.8246764 | 11.78664181 | 12.30565911 | -0.121059299 |
| homeostatic | 9dpa | 41.36187806 | 40.63751098 | 40.99969452 | -0.024322635 |
| homeostatic | 9dpa | 28.85999402 | 26.28144589 | 27.57071996 | -0.136801695 |
| homeostatic | 9dpa | 176.7324646 | 175.4159745 | 176.0742196 | -0.008777775 |
| homeostatic | 9dpa | 34.31474766 | 33.00984396 | 33.66229581 | -0.05160847 |
| homeostatic | 9dpa | 151.5506737 | 151.1905689 | 151.3706213 | -0.005899575 |
| homeostatic | 9dpa | 140.6551751 | 142.5993498 | 141.6272624 | 0.020435055 |
| homeostatic | 9dpa | 142.323659 | 139.4971842 | 140.9104216 | -0.028145741 |
| homeostatic | 9dpa | 22.95330661 | 23.67118541 | 23.31224601 | 0.042163807 |
| homeostatic | 9dpa | 73.42166971 | 73.92099466 | 73.67133219 | 0.013587698 |
| homeostatic | 9dpa | 124.7228985 | 134.7045292 | 129.7137139 | 0.111154685 |
| homeostatic | 9dpa | 25.77100746 | 25.89002909 | 25.83051828 | 0.018997732 |
| homeostatic | 9dpa | 17.58893564 | 19.34820962 | 18.46857263 | 0.136239254 |
| homeostatic | 9dpa | 255.0738113 | 252.2501137 | 253.6619625 | -0.014977378 |
| homeostatic | 9dpa | 59.70871778 | 58.76085428 | 59.23478603 | -0.023636529 |
| homeostatic | 9dpa | 57.40568558 | 53.99936388 | 55.70252473 | -0.089022217 |
| homeostatic | 9dpa | 82.0974504 | 82.57425535 | 82.33585287 | -0.008680188 |
| homeostatic | 9dpa | 145.5777718 | 143.3090044 | 144.4433881 | -0.021454612 |
| homeostatic | 9dpa | 145.5777718 | 143.3090044 | 144.4433881 | -0.021454612 |
| homeostatic | 9dpa | 128.4749821 | 128.0078191 | 128.2414006 | -0.006014358 |
| homeostatic | 9dpa | 175.3229887 | 177.5501499 | 176.4365693 | 0.02033594 |
| homeostatic | 9dpa | 52.05509259 | 53.856682 | 52.95588729 | 0.048960525 |
| homeostatic | 9dpa | 30.25303601 | 30.76746557 | 30.51025079 | 0.011194691 |

| | | | | | |
|---|---|---|---|---|---|
| homeostatic | 9dpa | 3507.61288 | 3516.22238 | 3511.91763 | 0.003760711 |
| homeostatic | 9dpa | 112.6751964 | 111.8159401 | 112.2455683 | -0.00608758 |
| homeostatic | 9dpa | 24.16949139 | 23.5477319 | 23.85861164 | -0.033620594 |
| homeostatic | 9dpa | 36.7326555 | 38.06951469 | 37.40108509 | 0.050713507 |
| homeostatic | 9dpa | 55.46686539 | 50.52392555 | 52.99539547 | -0.134931532 |
| homeostatic | 9dpa | 52.86668382 | 56.22968467 | 54.54818425 | 0.088046827 |
| homeostatic | 9dpa | 125.6637811 | 126.9758023 | 126.3197917 | 0.019009088 |
| homeostatic | 9dpa | 20.3060869 | 20.96392747 | 20.63500719 | 0.030799352 |
| homeostatic | 9dpa | 32.22297489 | 34.84462273 | 33.53379881 | 0.111578559 |
| homeostatic | 9dpa | 106.2933183 | 107.1788859 | 106.7361021 | 0.010333452 |
| homeostatic | 9dpa | 13.56916397 | 14.66668197 | 14.11792297 | 0.115408337 |
| homeostatic | 9dpa | 23.91110659 | 24.78199182 | 24.3465492 | 0.048506595 |
| homeostatic | 9dpa | 78.79100451 | 81.55888107 | 80.17494279 | 0.048602364 |
| homeostatic | 9dpa | 2806.637539 | 2797.087957 | 2801.862748 | -0.004407892 |
| homeostatic | 9dpa | 61.67902223 | 56.23007028 | 58.95454626 | -0.133971144 |
| homeostatic | 9dpa | 51.72180922 | 51.61386578 | 51.6678375 | -0.009739426 |
| homeostatic | 9dpa | 44.196297 | 43.61558802 | 43.90594251 | -0.021560225 |
| homeostatic | 9dpa | 28.1475578 | 28.05797504 | 28.10276642 | -0.019746507 |
| homeostatic | 9dpa | 302.3330193 | 290.444671 | 296.3888452 | -0.057887731 |
| homeostatic | 9dpa | 54.9768284 | 53.29803553 | 54.13743197 | -0.045828904 |
| homeostatic | 9dpa | 164.2456659 | 162.2596321 | 163.252649 | -0.012494646 |
| homeostatic | 9dpa | 107.8427353 | 107.2388046 | 107.54077 | -0.007915011 |
| homeostatic | 9dpa | 104.3017327 | 103.2860882 | 103.7939104 | -0.008772538 |
| homeostatic | 9dpa | 44.11789429 | 46.13464909 | 45.12627169 | 0.064177953 |
| homeostatic | 9dpa | 38.16971191 | 37.48629311 | 37.82800251 | -0.033684695 |
| homeostatic | 9dpa | 497.2776413 | 500.983205 | 499.1304232 | 0.011650169 |
| homeostatic | 9dpa | 41.46922212 | 38.44147646 | 39.95534929 | -0.108513763 |
| homeostatic | 9dpa | 47.66066569 | 48.46582496 | 48.06324533 | 0.030017586 |
| homeostatic | 9dpa | 41.06079465 | 40.73369424 | 40.89724444 | -0.016302923 |
| homeostatic | 9dpa | 28.12588172 | 27.95461748 | 28.0402496 | -0.015067402 |
| homeostatic | 9dpa | 558.0386137 | 553.9145803 | 555.976597 | -0.008397678 |
| homeostatic | 9dpa | 13.22263895 | 12.36896429 | 12.79580162 | -0.091536756 |
| homeostatic | 9dpa | 52.12152216 | 55.34711167 | 53.73431691 | 0.08570019 |
| homeostatic | 9dpa | 59.17179914 | 57.71243019 | 58.44211467 | -0.030347324 |
| homeostatic | 9dpa | 19.22751222 | 20.8010205 | 20.01426636 | 0.112509156 |
| homeostatic | 9dpa | 42.30589058 | 42.77994086 | 42.54291572 | 0.012657899 |
| homeostatic | 9dpa | 33.08060725 | 34.27474823 | 33.67767774 | 0.046778259 |
| homeostatic | 9dpa | 41.90492836 | 38.27111472 | 40.08802154 | -0.130653643 |
| homeostatic | 9dpa | 39.01001974 | 41.34932724 | 40.17967349 | 0.085397838 |
| homeostatic | 9dpa | 101.780605 | 100.043328 | 100.9119665 | -0.020445123 |
| homeostatic | 9dpa | 303.0774893 | 299.9067725 | 301.4921309 | -0.012439407 |
| homeostatic | 9dpa | 82.86272325 | 79.18416174 | 81.02344249 | -0.06607748 |
| homeostatic | 9dpa | 157.5531528 | 152.5545719 | 155.0538624 | -0.045541822 |
| homeostatic | 9dpa | 57.04841692 | 61.4475194 | 59.24796816 | 0.107472822 |
| homeostatic | 9dpa | 302.1784396 | 307.7045036 | 304.9414716 | 0.025024476 |

| | | | | | |
|---|---|---|---|---|---|
| homeostatic | 9dpa | 75.51171392 | 73.65802683 | 74.58487037 | -0.031462676 |
| homeostatic | 9dpa | 26.02356071 | 27.54092238 | 26.78224155 | 0.084039377 |
| homeostatic | 9dpa | 55.95975939 | 58.64192619 | 57.30084279 | 0.067527107 |
| homeostatic | 9dpa | 35.89519481 | 37.21527326 | 36.55523404 | 0.049613982 |
| homeostatic | 9dpa | 61.84305682 | 61.4254391 | 61.63424796 | -0.010176789 |
| homeostatic | 9dpa | 148.0948587 | 148.4194541 | 148.2571564 | -0.007323417 |
| homeostatic | 9dpa | 32.04124829 | 29.29393966 | 30.66759398 | -0.129098355 |
| homeostatic | 9dpa | 131.6296942 | 132.1517858 | 131.89074 | 0.005376341 |
| homeostatic | 9dpa | 21.14424159 | 22.8171426 | 21.9806921 | 0.109800521 |
| homeostatic | 9dpa | 33.90226186 | 35.41546952 | 34.65886569 | 0.062846703 |
| homeostatic | 9dpa | 33.90226186 | 35.41546952 | 34.65886569 | 0.062846703 |
| homeostatic | 9dpa | 184.8275223 | 184.1945884 | 184.5110553 | -0.009536915 |
| homeostatic | 9dpa | 15781.49395 | 15694.3486 | 15737.92127 | -0.007955325 |
| homeostatic | 9dpa | 32.31727123 | 32.8075459 | 32.56240857 | 0.013407617 |
| homeostatic | 9dpa | 68.71030999 | 65.56582562 | 67.1380678 | -0.066967582 |
| homeostatic | 9dpa | 29.49808321 | 31.28623523 | 30.39215922 | 0.084860564 |
| homeostatic | 9dpa | 21.5754307 | 22.95124384 | 22.26333727 | 0.086361874 |
| homeostatic | 9dpa | 75.84102569 | 76.76604355 | 76.30353462 | 0.01658906 |
| homeostatic | 9dpa | 31.32065629 | 32.44840644 | 31.88453136 | 0.048830359 |
| homeostatic | 9dpa | 339.2012651 | 336.4342728 | 337.817769 | -0.012107749 |
| homeostatic | 9dpa | 36.42852071 | 36.6478594 | 36.53819006 | 0.011543845 |
| homeostatic | 9dpa | 102.4968393 | 102.0288539 | 102.2628466 | -0.007260938 |
| homeostatic | 9dpa | 32.47188118 | 35.49914708 | 33.98551413 | 0.127516276 |
| homeostatic | 9dpa | 47.38435321 | 48.37206229 | 47.87820775 | 0.027643367 |
| homeostatic | 9dpa | 27.37314375 | 28.14926635 | 27.76120505 | 0.044693564 |
| homeostatic | 9dpa | 166.0377725 | 160.7990071 | 163.4183898 | -0.045973554 |
| homeostatic | 9dpa | 17.99895251 | 16.50230324 | 17.25062787 | -0.127543028 |
| homeostatic | 9dpa | 22700.18925 | 22775.42925 | 22737.80925 | 0.004888159 |
| homeostatic | 9dpa | 198.4279042 | 200.4553803 | 199.4416423 | 0.007566829 |
| homeostatic | 9dpa | 38.26670719 | 36.55408002 | 37.41039361 | -0.064871628 |
| homeostatic | 9dpa | 38.33828546 | 38.52889503 | 38.43359025 | 0.016550108 |
| homeostatic | 9dpa | 53.14948135 | 52.9936026 | 53.07154198 | -0.010431677 |
| homeostatic | 9dpa | 1304.569924 | 1300.056457 | 1302.31319 | -0.0040458 |
| homeostatic | 9dpa | 32.25856237 | 31.25638635 | 31.75747436 | -0.042050783 |
| homeostatic | 9dpa | 35.90537744 | 37.01749198 | 36.46143471 | 0.043700688 |
| homeostatic | 9dpa | 400.4989271 | 394.8390504 | 397.6689887 | -0.020951842 |
| homeostatic | 9dpa | 1247.677238 | 1253.874195 | 1250.775717 | 0.006511462 |
| homeostatic | 9dpa | 487.7982829 | 495.8132385 | 491.8057607 | 0.02427453 |
| homeostatic | 9dpa | 31.0181498 | 31.52203545 | 31.27009262 | 0.021026622 |
| homeostatic | 9dpa | 32.32050863 | 30.04338247 | 31.18194555 | -0.104557208 |
| homeostatic | 9dpa | 91.54982436 | 97.04386922 | 94.29684679 | 0.083743501 |
| homeostatic | 9dpa | 68755.97251 | 69152.75506 | 68954.36379 | 0.008303232 |
| homeostatic | 9dpa | 21.77874537 | 20.21688904 | 20.99781721 | -0.105451954 |
| homeostatic | 9dpa | 102.9384957 | 98.30376005 | 100.6211279 | -0.06559801 |
| homeostatic | 9dpa | 34.20561099 | 32.29500992 | 33.25031046 | -0.082827108 |

| | | | | | |
|---|---|---|---|---|---|
| homeostatic | 9dpa | 60.29850625 | 63.81866363 | 62.05858494 | 0.082495363 |
| homeostatic | 9dpa | 31.21802379 | 33.09319385 | 32.15560882 | 0.083327371 |
| homeostatic | 9dpa | 25.25590759 | 23.14937673 | 24.20264216 | -0.125803084 |
| homeostatic | 9dpa | 298.2377708 | 298.6439391 | 298.4408549 | 0.005902869 |
| homeostatic | 9dpa | 46.88365884 | 46.46898602 | 46.67632243 | -0.009554492 |
| homeostatic | 9dpa | 59.98578956 | 62.94387362 | 61.46483159 | 0.068731806 |
| homeostatic | 9dpa | 117.7226912 | 119.5689732 | 118.6458322 | 0.021475017 |
| homeostatic | 9dpa | 115.127795 | 113.8668467 | 114.4973208 | -0.006104356 |
| homeostatic | 9dpa | 5814.219248 | 5792.972921 | 5803.596084 | -0.004808612 |
| homeostatic | 9dpa | 28.50603282 | 29.35416305 | 28.93009793 | 0.04442001 |
| homeostatic | 9dpa | 81.57500553 | 81.65814153 | 81.61657353 | 0.007501787 |
| homeostatic | 9dpa | 19.06062631 | 17.48186722 | 18.27124676 | -0.124356211 |
| homeostatic | 9dpa | 39.39589311 | 39.70684868 | 39.5513709 | -0.009998237 |
| homeostatic | 9dpa | 2915.595719 | 2900.437113 | 2908.016416 | -0.007362127 |
| homeostatic | 9dpa | 946.1691336 | 939.3230641 | 942.7460988 | -0.009650055 |
| homeostatic | 9dpa | 63.5680861 | 64.35091305 | 63.95949958 | 0.01760646 |
| homeostatic | 9dpa | 63.69516315 | 58.43830704 | 61.0667351 | -0.123507851 |
| homeostatic | 9dpa | 40.13885313 | 36.84462007 | 38.4917366 | -0.123231198 |
| homeostatic | 9dpa | 30.90626437 | 30.22094502 | 30.5636047 | -0.01581761 |
| homeostatic | 9dpa | 35.89370198 | 36.63267706 | 36.26318952 | 0.020120075 |
| homeostatic | 9dpa | 40.48220222 | 41.73391034 | 41.10805628 | 0.043686234 |
| homeostatic | 9dpa | 15.95752395 | 14.64696983 | 15.30224689 | -0.123266794 |
| homeostatic | 9dpa | 397.5876926 | 400.6163648 | 399.1020287 | 0.007660944 |
| homeostatic | 9dpa | 57.16287416 | 52.52693322 | 54.84490369 | -0.122640923 |
| homeostatic | 9dpa | 22.39230328 | 21.84948742 | 22.12089535 | -0.023012694 |
| homeostatic | 9dpa | 27.08404706 | 27.79695423 | 27.44050065 | 0.020016517 |
| homeostatic | 9dpa | 95.36736718 | 96.66360932 | 96.01548825 | 0.009185906 |
| homeostatic | 9dpa | 27.55012241 | 28.41261355 | 27.98136798 | 0.042633898 |
| homeostatic | 9dpa | 39.63397863 | 36.93916514 | 38.28657188 | -0.101647724 |
| homeostatic | 9dpa | 22.03613989 | 22.49901304 | 22.26757646 | 0.025485334 |
| homeostatic | 9dpa | 64.39795873 | 61.73875082 | 63.06835478 | -0.060191705 |
| homeostatic | 9dpa | 48.70280019 | 47.67807289 | 48.19043654 | -0.025374713 |
| homeostatic | 9dpa | 141.8915151 | 141.3332372 | 141.6123762 | -0.012430476 |
| homeostatic | 9dpa | 332.1666714 | 320.3822786 | 326.274475 | -0.052418613 |
| homeostatic | 9dpa | 102.9267292 | 104.7505578 | 103.8386435 | 0.023791631 |
| homeostatic | 9dpa | 72.73335119 | 74.28099275 | 73.50717197 | 0.022383484 |
| homeostatic | 9dpa | 27.60668054 | 28.81738466 | 28.2120326 | 0.061553953 |
| homeostatic | 9dpa | 39.52680318 | 36.88963542 | 38.2082193 | -0.101120297 |
| homeostatic | 9dpa | 1472.736487 | 1479.488428 | 1476.112458 | 0.006321237 |
| homeostatic | 9dpa | 77.93048672 | 78.84895231 | 78.38971952 | 0.018708358 |
| homeostatic | 9dpa | 44.60494714 | 46.47612214 | 45.54053464 | 0.05861264 |
| homeostatic | 9dpa | 53.51156344 | 51.37425782 | 52.44291063 | -0.058607892 |
| homeostatic | 9dpa | 58.91469792 | 58.86218707 | 58.8884425 | -0.009733925 |
| homeostatic | 9dpa | 388.3639458 | 387.0322621 | 387.698104 | -0.006828205 |
| homeostatic | 9dpa | 58.96619932 | 58.34855648 | 58.6573779 | -0.010093492 |

| | | | | | |
|---|---|---|---|---|---|
| homeostatic | 9dpa | 49.2027082 | 49.757991 | 49.4803496 | 0.022885966 |
| homeostatic | 9dpa | 28.89552085 | 30.04521956 | 29.47037021 | 0.059427175 |
| homeostatic | 9dpa | 28.89552085 | 30.04521956 | 29.47037021 | 0.059427175 |
| homeostatic | 9dpa | 28.89552085 | 30.04521956 | 29.47037021 | 0.059427175 |
| homeostatic | 9dpa | 72.34843194 | 73.51203195 | 72.93023195 | 0.023779527 |
| homeostatic | 9dpa | 42.1683457 | 45.82850235 | 43.99842403 | 0.119568568 |
| homeostatic | 9dpa | 21.42857002 | 20.58492588 | 21.00674795 | -0.057216532 |
| homeostatic | 9dpa | 76.91720332 | 75.33453747 | 76.12587039 | -0.025864764 |
| homeostatic | 9dpa | 105.9022558 | 106.9025884 | 106.4024221 | 0.008560796 |
| homeostatic | 9dpa | 98.00320602 | 96.17154767 | 97.08737684 | -0.031007756 |
| homeostatic | 9dpa | 23.35795089 | 21.79846195 | 22.57820642 | -0.099577473 |
| homeostatic | 9dpa | 29.06599482 | 27.57754506 | 28.32176994 | -0.0772224 |
| homeostatic | 9dpa | 93.41832673 | 94.03929476 | 93.72881074 | 0.012504381 |
| homeostatic | 9dpa | 61.89627978 | 62.5845757 | 62.24042774 | 0.010787329 |
| homeostatic | 9dpa | 22.11688902 | 22.46900437 | 22.29294669 | 0.024490409 |
| homeostatic | 9dpa | 70.89860558 | 68.02594538 | 69.46227548 | -0.059392872 |
| homeostatic | 9dpa | 37.94472479 | 40.09226975 | 39.01849727 | 0.078092406 |
| homeostatic | 9dpa | 3691.565869 | 3680.855672 | 3686.21077 | -0.003719527 |
| homeostatic | 9dpa | 22.82078532 | 21.02548895 | 21.92313713 | -0.117897398 |
| homeostatic | 9dpa | 42.45568559 | 40.16030924 | 41.30799742 | -0.078835314 |
| homeostatic | 9dpa | 43.87913244 | 44.80322851 | 44.34118048 | 0.026824781 |
| homeostatic | 9dpa | 20.12872786 | 18.80824535 | 19.46848661 | -0.09851199 |
| homeostatic | 9dpa | 64.31008921 | 63.69237745 | 64.00123333 | -0.00682869 |
| homeostatic | 9dpa | 59.68405435 | 56.55402625 | 58.1190403 | -0.077455097 |
| homeostatic | 9dpa | 153.0547029 | 157.6963654 | 155.3755342 | 0.043210479 |
| homeostatic | 9dpa | 57.10988914 | 52.6818431 | 54.89586612 | -0.116611523 |
| homeostatic | 9dpa | 35.53558325 | 35.77349149 | 35.65453737 | 0.015323563 |
| homeostatic | 9dpa | 115.5798994 | 120.5359374 | 118.0579184 | 0.060189737 |
| homeostatic | 9dpa | 74.11448739 | 75.00449105 | 74.55948922 | 0.017016393 |
| homeostatic | 9dpa | 634.0681568 | 630.6413729 | 632.3547649 | -0.007149166 |
| homeostatic | 9dpa | 146.5414721 | 146.8228351 | 146.6821536 | -0.004994343 |
| homeostatic | 9dpa | 1135.957047 | 1139.977118 | 1137.967082 | 0.004322199 |
| homeostatic | 9dpa | 46.0615711 | 47.32160295 | 46.69158703 | 0.039896882 |
| homeostatic | 9dpa | 46.68186833 | 47.90645751 | 47.29416292 | 0.038724348 |
| homeostatic | 9dpa | 200.1846875 | 190.669999 | 195.4273432 | -0.070227357 |
| homeostatic | 9dpa | 34.5628113 | 35.1770272 | 34.86991925 | 0.018903032 |
| homeostatic | 9dpa | 45.13506055 | 45.75771847 | 45.44638951 | 0.021193611 |
| homeostatic | 9dpa | 127.8813356 | 131.561155 | 129.7212453 | 0.041393402 |
| homeostatic | 9dpa | 101.8337769 | 97.8000787 | 99.81692778 | -0.057746395 |
| homeostatic | 9dpa | 46.24313794 | 43.89991199 | 45.07152496 | -0.07367291 |
| homeostatic | 9dpa | 22.22895631 | 20.76789996 | 21.49842814 | -0.096598702 |
| homeostatic | 9dpa | 31.4814575 | 32.65143979 | 32.06644865 | 0.054749996 |
| homeostatic | 9dpa | 43.10160027 | 41.81522657 | 42.45841342 | -0.046837506 |
| homeostatic | 9dpa | 204.570056 | 198.6501339 | 201.6100949 | -0.042407899 |
| homeostatic | 9dpa | 221.1537752 | 214.956942 | 218.0553586 | -0.041295859 |

| | | | | | |
|---|---|---|---|---|---|
| homeostatic | 9dpa | 126.4318655 | 131.7946188 | 129.1132422 | 0.05981872 |
| homeostatic | 9dpa | 32.67673066 | 31.06985036 | 31.87329051 | -0.0747213 |
| homeostatic | 9dpa | 73.62936744 | 75.09686961 | 74.36311853 | 0.028466953 |
| homeostatic | 9dpa | 411.7554415 | 409.8488924 | 410.802167 | -0.00379235 |
| homeostatic | 9dpa | 20.97142326 | 19.3956853 | 20.18355428 | -0.114533673 |
| homeostatic | 9dpa | 13.32477633 | 14.03947189 | 13.68212411 | 0.07732755 |
| homeostatic | 9dpa | 18.51122014 | 20.05091235 | 19.28106625 | 0.114382751 |
| homeostatic | 9dpa | 46.45283002 | 42.93488064 | 44.69385533 | -0.114029727 |
| homeostatic | 9dpa | 65.70229021 | 61.54372059 | 63.6230054 | -0.094826233 |
| homeostatic | 9dpa | 44.6892043 | 46.52263931 | 45.60592181 | 0.058082099 |
| homeostatic | 9dpa | 44.17953347 | 42.45037031 | 43.31495189 | -0.057555971 |
| homeostatic | 9dpa | 98.94819795 | 102.305945 | 100.6270715 | 0.046668103 |
| homeostatic | 9dpa | 65.73881362 | 64.83010585 | 65.28445974 | -0.020196528 |
| homeostatic | 9dpa | 79.17943103 | 81.32092925 | 80.25018014 | 0.039962074 |
| homeostatic | 9dpa | 55.32601169 | 54.33675393 | 54.83138281 | -0.020269955 |
| homeostatic | 9dpa | 53.69026181 | 53.29882849 | 53.49454515 | -0.015972843 |
| homeostatic | 9dpa | 119.6205155 | 118.4745384 | 119.0475269 | -0.007071191 |
| homeostatic | 9dpa | 39.16006529 | 38.62721016 | 38.89363773 | -0.012537249 |
| homeostatic | 9dpa | 39.57919068 | 39.7424045 | 39.66079759 | 0.01540281 |
| homeostatic | 9dpa | 254.4774152 | 250.3894684 | 252.4334418 | -0.022962992 |
| homeostatic | 9dpa | 106.6212896 | 107.6529439 | 107.1371167 | 0.013712099 |
| homeostatic | 9dpa | 111.6135155 | 113.6970373 | 112.6552764 | 0.029228896 |
| homeostatic | 9dpa | 30.79476262 | 32.37568134 | 31.58522198 | 0.073017053 |
| homeostatic | 9dpa | 61.48405589 | 60.3116255 | 60.8978407 | -0.026111322 |
| homeostatic | 9dpa | 82.13968487 | 83.27755533 | 82.7086201 | 0.015983494 |
| homeostatic | 9dpa | 19.55867142 | 20.53663559 | 20.04765351 | 0.071298482 |
| homeostatic | 9dpa | 23.26076998 | 24.54368005 | 23.90222502 | 0.077769502 |
| homeostatic | 9dpa | 101.1893831 | 106.5426378 | 103.8660104 | 0.075101541 |
| homeostatic | 9dpa | 29.53247027 | 31.52637037 | 30.52942032 | 0.093225186 |
| homeostatic | 9dpa | 41.73205577 | 45.07723115 | 43.40464346 | 0.111479781 |
| homeostatic | 9dpa | 77.46743641 | 76.92555264 | 77.19649452 | -0.007366196 |
| homeostatic | 9dpa | 41.49231644 | 40.82709576 | 41.1597061 | -0.019544252 |
| homeostatic | 9dpa | 2098.613917 | 2095.545481 | 2097.079699 | -0.002660292 |
| homeostatic | 9dpa | 1519.819986 | 1516.373863 | 1518.096924 | -0.003724186 |
| homeostatic | 9dpa | 52.55891451 | 51.2001021 | 51.8795083 | -0.037962418 |
| homeostatic | 9dpa | 129.8426887 | 129.4440148 | 129.6433518 | -0.008643593 |
| homeostatic | 9dpa | 19.22751222 | 20.75192419 | 19.9897182 | 0.110482781 |
| homeostatic | 9dpa | 279.822356 | 277.4721984 | 278.6472772 | -0.014158637 |
| homeostatic | 9dpa | 71.91522627 | 72.1767326 | 72.04597944 | 0.014687536 |
| homeostatic | 9dpa | 42.0268662 | 39.96445107 | 40.99565863 | -0.071807408 |
| homeostatic | 9dpa | 41.31941277 | 40.09665697 | 40.70803487 | -0.038463888 |
| homeostatic | 9dpa | 44.3125405 | 42.6849539 | 43.4987472 | -0.054931973 |
| homeostatic | 9dpa | 44.3125405 | 42.6849539 | 43.4987472 | -0.054931973 |
| homeostatic | 9dpa | 740.0220508 | 745.0572383 | 742.5396445 | 0.008629772 |
| homeostatic | 9dpa | 10.15040455 | 10.88012107 | 10.51526281 | 0.100137314 |

| | | | | | |
|---|---|---|---|---|---|
| homeostatic | 9dpa | 22.93092447 | 21.49797185 | 22.21444816 | -0.093084807 |
| homeostatic | 9dpa | 282.3148383 | 277.5173327 | 279.9160855 | -0.023074031 |
| homeostatic | 9dpa | 111.6117038 | 110.5204499 | 111.0660768 | -0.011181572 |
| homeostatic | 9dpa | 31.13833024 | 32.3083014 | 31.72331582 | 0.054431102 |
| homeostatic | 9dpa | 37.45302037 | 37.12052917 | 37.28677477 | -0.014698141 |
| homeostatic | 9dpa | 25.27877047 | 25.7444584 | 25.51161443 | 0.026653919 |
| homeostatic | 9dpa | 259.0049519 | 257.5040826 | 258.2545173 | -0.006240623 |
| homeostatic | 9dpa | 15.47038556 | 15.02973873 | 15.25006215 | -0.043026537 |
| homeostatic | 9dpa | 297.2720707 | 297.7663955 | 297.5192331 | 0.003696081 |
| homeostatic | 9dpa | 29.10167854 | 29.17553648 | 29.13860751 | 0.014907718 |
| homeostatic | 9dpa | 32.26216107 | 31.61710461 | 31.93963284 | -0.009888742 |
| homeostatic | 9dpa | 681.2661964 | 678.0651716 | 679.665684 | -0.005916848 |
| homeostatic | 9dpa | 192.3412319 | 190.5085114 | 191.4248717 | -0.011067314 |
| homeostatic | 9dpa | 189.0885237 | 191.0226984 | 190.055611 | 0.016084476 |
| homeostatic | 9dpa | 212.1256326 | 208.2047911 | 210.1652118 | -0.028079364 |
| homeostatic | 9dpa | 27.81291112 | 28.23716915 | 28.02504014 | 0.022447288 |
| homeostatic | 9dpa | 27.51383137 | 26.18901219 | 26.85142178 | -0.069662044 |
| homeostatic | 9dpa | 205.187164 | 202.942874 | 204.065019 | -0.016348791 |
| homeostatic | 9dpa | 34.52242908 | 34.28520968 | 34.40381938 | -0.008480359 |
| homeostatic | 9dpa | 46.69623226 | 48.01129726 | 47.35376476 | 0.037051875 |
| homeostatic | 9dpa | 52.4531819 | 49.97066286 | 51.21192238 | -0.071209972 |
| homeostatic | 9dpa | 900.9077357 | 906.6231185 | 903.7654271 | 0.008238361 |
| homeostatic | 9dpa | 34.14904845 | 32.80172179 | 33.47538512 | -0.059965353 |
| homeostatic | 9dpa | 38.88444663 | 37.87369171 | 38.37906917 | -0.039734494 |
| homeostatic | 9dpa | 86.83091362 | 86.26087199 | 86.54589281 | -0.013429522 |
| homeostatic | 9dpa | 59.3015321 | 60.17254532 | 59.73703871 | 0.020933011 |
| homeostatic | 9dpa | 129.9349481 | 129.3470039 | 129.640976 | -0.007796236 |
| homeostatic | 9dpa | 33.4995015 | 33.81489796 | 33.65719973 | 0.018017577 |
| homeostatic | 9dpa | 28.63839521 | 30.85561179 | 29.7470035 | 0.106774637 |
| homeostatic | 9dpa | 71.52209043 | 72.36629975 | 71.94419509 | 0.016793352 |
| homeostatic | 9dpa | 23.99732696 | 25.52762895 | 24.76247796 | 0.089384016 |
| homeostatic | 9dpa | 577.2188824 | 586.3079338 | 581.7634081 | 0.022028804 |
| homeostatic | 9dpa | 70.8333379 | 70.3265182 | 70.57992805 | -0.010403268 |
| homeostatic | 9dpa | 33.03893155 | 34.78761229 | 33.91327192 | 0.073105287 |
| homeostatic | 9dpa | 50.18231183 | 50.72075849 | 50.45153516 | 0.009444797 |
| homeostatic | 9dpa | 62.45331876 | 59.53403497 | 60.99367687 | -0.069962218 |
| homeostatic | 9dpa | 20.27970162 | 19.06649791 | 19.67309976 | -0.089914435 |
| homeostatic | 9dpa | 121.4380931 | 122.9777047 | 122.2078989 | 0.019680595 |
| homeostatic | 9dpa | 91.4632622 | 92.38691716 | 91.92508968 | 0.012169719 |
| homeostatic | 9dpa | 68.95340436 | 67.38782926 | 68.17061681 | -0.035449969 |
| homeostatic | 9dpa | 100.8988995 | 100.3871183 | 100.6430089 | -0.009824773 |
| homeostatic | 9dpa | 668.3562573 | 665.707635 | 667.0319461 | -0.004492909 |
| homeostatic | 9dpa | 173.0613511 | 171.6410825 | 172.3512168 | -0.012241264 |
| homeostatic | 9dpa | 128.5726875 | 125.4703769 | 127.0215322 | -0.036017423 |
| homeostatic | 9dpa | 200.6630066 | 197.8354863 | 199.2492465 | -0.021243115 |

| | | | | | |
|---|---|---|---|---|---|
| homeostatic | 9dpa | 28.87420107 | 27.82245047 | 28.34832577 | -0.051697206 |
| homeostatic | 9dpa | 128.5923931 | 129.6885959 | 129.1404945 | 0.007559924 |
| homeostatic | 9dpa | 62.95517021 | 61.40008303 | 62.17762662 | -0.037715982 |
| homeostatic | 9dpa | 96.35435205 | 97.30978778 | 96.83206992 | 0.015028948 |
| homeostatic | 9dpa | 40.21126532 | 38.30645155 | 39.25885843 | -0.069442949 |
| homeostatic | 9dpa | 31.92855313 | 32.82851276 | 32.37853295 | 0.03692312 |
| homeostatic | 9dpa | 143.2218177 | 147.0287607 | 145.1252892 | 0.038078601 |
| homeostatic | 9dpa | 67.90963699 | 67.25245407 | 67.58104553 | -0.009301215 |
| homeostatic | 9dpa | 178.4428818 | 176.5376982 | 177.49029 | -0.017954112 |
| homeostatic | 9dpa | 120.1688322 | 120.8050804 | 120.4869563 | 0.012281207 |
| homeostatic | 9dpa | 219.0484833 | 217.342618 | 218.1955507 | -0.009842287 |
| homeostatic | 9dpa | 135.1801553 | 136.3889607 | 135.784558 | 0.008619619 |
| homeostatic | 9dpa | 87.6489828 | 81.57049869 | 84.60974074 | -0.103588885 |
| homeostatic | 9dpa | 22.91108398 | 22.75211818 | 22.83160108 | -0.022484698 |
| homeostatic | 9dpa | 44.33204725 | 42.69821907 | 43.51513316 | -0.053463766 |
| homeostatic | 9dpa | 28.45744966 | 27.39244412 | 27.92494689 | -0.056691119 |
| homeostatic | 9dpa | 109.402306 | 110.4334097 | 109.9178579 | 0.011125606 |
| homeostatic | 9dpa | 272.8423681 | 270.5039278 | 271.6731479 | -0.014667778 |
| homeostatic | 9dpa | 18.10257989 | 18.63642942 | 18.36950466 | 0.037970535 |
| homeostatic | 9dpa | 21.17005451 | 20.19248525 | 20.68126988 | -0.066596755 |
| homeostatic | 9dpa | 220.0670697 | 221.6263794 | 220.8467246 | 0.007198416 |
| homeostatic | 9dpa | 227.2475206 | 226.6288486 | 226.9381846 | 0.004707499 |
| homeostatic | 9dpa | 62.61600536 | 62.41608521 | 62.51604528 | 0.007463383 |
| homeostatic | 9dpa | 36.26732736 | 33.78252719 | 35.02492728 | -0.102430186 |
| homeostatic | 9dpa | 4960.614083 | 4973.487215 | 4967.050649 | 0.003703147 |
| homeostatic | 9dpa | 211.6525494 | 209.6083667 | 210.630458 | -0.010754419 |
| homeostatic | 9dpa | 537.2369325 | 535.5604997 | 536.3987161 | -0.003626302 |
| homeostatic | 9dpa | 29.34771331 | 30.39736223 | 29.87253777 | 0.048885463 |
| homeostatic | 9dpa | 80.54201523 | 80.52833744 | 80.53517634 | 0.008808109 |
| homeostatic | 9dpa | 49.59501163 | 50.41649549 | 50.00575356 | 0.019266572 |
| homeostatic | 9dpa | 86.01579021 | 85.85606255 | 85.93592638 | -0.00780585 |
| homeostatic | 9dpa | 166.2021113 | 164.6036917 | 165.4029015 | -0.010746342 |
| homeostatic | 9dpa | 88.42962961 | 90.16322967 | 89.29642964 | 0.025660752 |
| homeostatic | 9dpa | 83.8829217 | 85.98205349 | 84.9324876 | 0.035794972 |
| homeostatic | 9dpa | 27.4611518 | 28.51590363 | 27.98852771 | 0.053672183 |
| homeostatic | 9dpa | 35.16815361 | 35.52476269 | 35.34645815 | 0.018879266 |
| homeostatic | 9dpa | 66.87476906 | 67.70830922 | 67.29153914 | 0.009428011 |
| homeostatic | 9dpa | 84.58795499 | 83.59071711 | 84.08933605 | -0.016409937 |
| homeostatic | 9dpa | 62.16081357 | 59.26724368 | 60.71402863 | -0.068507055 |
| homeostatic | 9dpa | 280.741856 | 278.5490557 | 279.6454558 | -0.011903804 |
| homeostatic | 9dpa | 57.51009524 | 53.59627588 | 55.55318556 | -0.10100056 |
| homeostatic | 9dpa | 295.5223196 | 294.6866134 | 295.1044665 | -0.003349243 |
| homeostatic | 9dpa | 61.01179534 | 60.46350252 | 60.73764893 | -0.012870582 |
| homeostatic | 9dpa | 446.6815009 | 447.5209223 | 447.1012116 | 0.004358388 |
| homeostatic | 9dpa | 44.96509485 | 42.38363111 | 43.67436298 | -0.083987337 |

| | | | | | |
|---|---|---|---|---|---|
| homeostatic | 9dpa | 635.4332071 | 632.3165389 | 633.874873 | -0.008844767 |
| homeostatic | 9dpa | 21.84604273 | 20.57903489 | 21.21253881 | -0.086478598 |
| homeostatic | 9dpa | 54.1124826 | 56.62533873 | 55.36891066 | 0.065378357 |
| homeostatic | 9dpa | 164.3789291 | 157.6515293 | 161.0152292 | -0.06035873 |
| homeostatic | 9dpa | 467.9803009 | 465.6656391 | 466.82297 | -0.007700593 |
| homeostatic | 9dpa | 80.69319691 | 81.27748719 | 80.98534205 | 0.011753074 |
| homeostatic | 9dpa | 17.97206951 | 18.60489856 | 18.28848404 | 0.049596854 |
| homeostatic | 9dpa | 506.8557273 | 513.4763708 | 510.166049 | 0.017565466 |
| homeostatic | 9dpa | 37.41059905 | 36.13422051 | 36.77240978 | -0.049801009 |
| homeostatic | 9dpa | 118.1042855 | 119.0286174 | 118.5664515 | 0.00954025 |
| homeostatic | 9dpa | 39.16406539 | 39.71362395 | 39.43884467 | 0.022779189 |
| homeostatic | 9dpa | 31.95924328 | 34.24296685 | 33.10110507 | 0.099449893 |
| homeostatic | 9dpa | 37.76962888 | 40.01590578 | 38.89276733 | 0.082534179 |
| homeostatic | 9dpa | 29.99142394 | 28.3115 | 29.15146197 | -0.083389174 |
| homeostatic | 9dpa | 25.57685752 | 26.24145983 | 25.90915868 | 0.031449109 |
| homeostatic | 9dpa | 29.83857869 | 29.98624883 | 29.91241376 | -0.00978415 |
| homeostatic | 9dpa | 200.5441274 | 199.0689718 | 199.8065496 | -0.006745062 |
| homeostatic | 9dpa | 73.04081755 | 69.78274815 | 71.41178285 | -0.06588426 |
| homeostatic | 9dpa | 29.27976094 | 31.03312891 | 30.15644493 | 0.083018515 |
| homeostatic | 9dpa | 114.8002113 | 116.3609881 | 115.5805997 | 0.015867034 |
| homeostatic | 9dpa | 180.105206 | 180.3371026 | 180.2211543 | 0.003528241 |
| homeostatic | 9dpa | 45.42053276 | 46.27321581 | 45.84687429 | 0.009172142 |
| homeostatic | 9dpa | 71.03822512 | 71.73119606 | 71.38471059 | 0.011073273 |
| homeostatic | 9dpa | 21.49887841 | 21.07039137 | 21.28463489 | -0.027781316 |
| homeostatic | 9dpa | 76.23423912 | 72.66644303 | 74.45034108 | -0.068979682 |
| homeostatic | 9dpa | 157.2335603 | 158.9018816 | 158.067721 | 0.012057284 |
| homeostatic | 9dpa | 80.08088875 | 77.44251134 | 78.76170005 | -0.048310877 |
| homeostatic | 9dpa | 32.3273611 | 31.27280235 | 31.80008172 | -0.048668639 |
| homeostatic | 9dpa | 29.87068603 | 27.91899188 | 28.89483895 | -0.097599315 |
| homeostatic | 9dpa | 37.31635669 | 39.51075622 | 38.41355646 | 0.081689954 |
| homeostatic | 9dpa | 31.61420987 | 32.65034294 | 32.1322764 | 0.04759801 |
| homeostatic | 9dpa | 157.8678247 | 156.5432392 | 157.2055319 | -0.008412755 |
| homeostatic | 9dpa | 40.22129025 | 40.43760137 | 40.32944581 | 0.007421273 |
| homeostatic | 9dpa | 20.86602788 | 19.48905329 | 20.17754059 | -0.097047623 |
| homeostatic | 9dpa | 22.18255278 | 21.45736352 | 21.81995815 | -0.04797792 |
| homeostatic | 9dpa | 36.77066987 | 36.31504543 | 36.54285765 | -0.02113268 |
| homeostatic | 9dpa | 17.14075922 | 16.3859106 | 16.76333491 | -0.064647308 |
| homeostatic | 9dpa | 53.67589869 | 52.86422173 | 53.27006021 | -0.025553359 |
| homeostatic | 9dpa | 16.97103601 | 18.15484022 | 17.56293812 | 0.096565486 |
| homeostatic | 9dpa | 278.26812 | 278.138935 | 278.2035275 | -0.004369627 |
| homeostatic | 9dpa | 52.80783732 | 53.51031223 | 53.15907478 | 0.012737825 |
| homeostatic | 9dpa | 25.18668092 | 26.3290585 | 25.75786971 | 0.063343569 |
| homeostatic | 9dpa | 12.54524538 | 11.81481339 | 12.18002939 | -0.083901233 |
| homeostatic | 9dpa | 164.9225211 | 164.0007513 | 164.4616362 | -0.009171291 |
| homeostatic | 9dpa | 41.33776326 | 40.23557006 | 40.78666666 | -0.034266901 |

| | | | | | |
|---|---|---|---|---|---|
| homeostatic | 9dpa | 19.84392739 | 18.5546392 | 19.19928329 | -0.096264599 |
| homeostatic | 9dpa | 126.3885228 | 125.5032723 | 125.9458975 | -0.004760921 |
| homeostatic | 9dpa | 164.5086177 | 165.5849239 | 165.0467708 | 0.011742902 |
| homeostatic | 9dpa | 62.68786952 | 64.787792 | 63.73783076 | 0.047557217 |
| homeostatic | 9dpa | 46.4601046 | 45.90234606 | 46.18122533 | -0.009114118 |
| homeostatic | 9dpa | 3313.719675 | 3306.032261 | 3309.875968 | -0.003585454 |
| homeostatic | 9dpa | 58.62684014 | 56.69668649 | 57.66176331 | -0.04895525 |
| homeostatic | 9dpa | 35.44634525 | 34.74179689 | 35.09407107 | -0.027214308 |
| homeostatic | 9dpa | 36.32722544 | 34.01040829 | 35.16881687 | -0.095179665 |
| homeostatic | 9dpa | 20.01092293 | 19.51885815 | 19.76489054 | -0.033988589 |
| homeostatic | 9dpa | 49.42411385 | 47.31761694 | 48.37086539 | -0.063357425 |
| homeostatic | 9dpa | 682.5800241 | 681.036741 | 681.8083825 | -0.002182257 |
| homeostatic | 9dpa | 73.12468335 | 72.45935872 | 72.79202103 | -0.014759094 |
| homeostatic | 9dpa | 54.11689397 | 51.83458043 | 52.9757372 | -0.062141741 |
| homeostatic | 9dpa | 22.86514967 | 24.41170356 | 23.63842661 | 0.094847119 |
| homeostatic | 9dpa | 66.24654656 | 65.33055874 | 65.78855265 | -0.018077651 |
| homeostatic | 9dpa | 23.37135828 | 22.1160738 | 22.74371604 | -0.078904253 |
| homeostatic | 9dpa | 19.55054513 | 18.73215198 | 19.14134855 | -0.061591572 |
| homeostatic | 9dpa | 46.94296191 | 44.90478701 | 45.92387446 | -0.063956418 |
| homeostatic | 9dpa | 97.69467847 | 98.29491846 | 97.99479846 | 0.010590164 |
| homeostatic | 9dpa | 74.91352162 | 75.75695683 | 75.33523923 | 0.013317481 |
| homeostatic | 9dpa | 100.8145235 | 94.48817059 | 97.65134706 | -0.093748661 |
| homeostatic | 9dpa | 142.6063844 | 143.5716229 | 143.0890037 | 0.004127039 |
| homeostatic | 9dpa | 68.39615904 | 69.09124744 | 68.74370324 | 0.015182145 |
| homeostatic | 9dpa | 19.19114393 | 19.6393763 | 19.41526012 | 0.037063014 |
| homeostatic | 9dpa | 28.88390949 | 28.64722572 | 28.76556761 | -0.012904008 |
| homeostatic | 9dpa | 42.61232438 | 39.95391838 | 41.28312138 | -0.092965962 |
| homeostatic | 9dpa | 24.42413714 | 26.0326496 | 25.22839337 | 0.092945969 |
| homeostatic | 9dpa | 38.25439307 | 38.31094527 | 38.28266917 | -0.010974343 |
| homeostatic | 9dpa | 86.42086284 | 84.68155039 | 85.55120662 | -0.030277537 |
| homeostatic | 9dpa | 72.80194069 | 72.23954656 | 72.52074362 | -0.014448334 |
| homeostatic | 9dpa | 66.75266597 | 69.05844724 | 67.9055566 | 0.048877265 |
| homeostatic | 9dpa | 21134.8334 | 21074.49588 | 21104.66464 | -0.004127709 |
| homeostatic | 9dpa | 27.65176562 | 28.53739261 | 28.09457911 | 0.04656746 |
| homeostatic | 9dpa | 95.08861497 | 97.53117143 | 96.3098932 | 0.034612661 |
| homeostatic | 9dpa | 51.45349121 | 50.56365909 | 51.00857515 | -0.019070406 |
| homeostatic | 9dpa | 72.52942553 | 68.77086479 | 70.65014516 | -0.076140443 |
| homeostatic | 9dpa | 19.16845148 | 19.12180735 | 19.14512942 | -0.022464772 |
| homeostatic | 9dpa | 34.85537959 | 35.05776711 | 34.95657335 | -0.009384277 |
| homeostatic | 9dpa | 47.11464417 | 45.16988973 | 46.14226695 | -0.061111648 |
| homeostatic | 9dpa | 235.5219637 | 234.1388917 | 234.8304277 | -0.003059562 |
| homeostatic | 9dpa | 73.91654678 | 72.36593748 | 73.14124213 | -0.028782878 |
| homeostatic | 9dpa | 151.2758954 | 150.8700957 | 151.0729956 | -0.003611554 |
| homeostatic | 9dpa | 78.56620104 | 78.21398414 | 78.39009259 | -0.008147702 |
| homeostatic | 9dpa | 83.47819028 | 82.13761327 | 82.80790178 | -0.01795946 |

| | | | | | |
|---|---|---|---|---|---|
| homeostatic | 9dpa | 30.50914687 | 30.13625723 | 30.32270205 | -0.013034578 |
| homeostatic | 9dpa | 2951.531504 | 2946.194523 | 2948.863013 | -0.002165483 |
| homeostatic | 9dpa | 119.0141196 | 119.6939676 | 119.3540436 | 0.010325051 |
| homeostatic | 9dpa | 151.5971035 | 146.6357163 | 149.1164099 | -0.047589563 |
| homeostatic | 9dpa | 34.20031759 | 33.92723426 | 34.06377592 | -0.015153835 |
| homeostatic | 9dpa | 23.16837776 | 22.41651595 | 22.79244686 | -0.043159521 |
| homeostatic | 9dpa | 138.394823 | 136.48721 | 137.4410165 | -0.02227934 |
| homeostatic | 9dpa | 25.53072694 | 26.07672836 | 25.80372765 | 0.030180517 |
| homeostatic | 9dpa | 22.2093795 | 21.07315767 | 21.64126859 | -0.075753969 |
| homeostatic | 9dpa | 874.8657783 | 871.6127137 | 873.239246 | -0.003256007 |
| homeostatic | 9dpa | 16.53556203 | 17.05164693 | 16.79360448 | 0.027406106 |
| homeostatic | 9dpa | 20.22805797 | 20.58206949 | 20.40506373 | 0.02193559 |
| homeostatic | 9dpa | 25.87387458 | 24.3134278 | 25.09365119 | -0.09011448 |
| homeostatic | 9dpa | 687.6415861 | 686.3599397 | 687.0007629 | -0.002165268 |
| homeostatic | 9dpa | 17.9081645 | 18.89503123 | 18.40159787 | 0.075702521 |
| homeostatic | 9dpa | 244.119162 | 246.8409908 | 245.4800764 | 0.016099004 |
| homeostatic | 9dpa | 39.44566903 | 41.02977252 | 40.23772078 | 0.057600987 |
| homeostatic | 9dpa | 29.36093082 | 31.23145067 | 30.29619075 | 0.089037794 |
| homeostatic | 9dpa | 160.5054291 | 159.5706922 | 160.0380607 | -0.010817147 |
| homeostatic | 9dpa | 167.0798498 | 167.2830592 | 167.1814545 | -0.006290127 |
| homeostatic | 9dpa | 254.9263956 | 268.6822314 | 261.8043135 | 0.075918164 |
| homeostatic | 9dpa | 41.04382519 | 39.00158322 | 40.02270421 | -0.074039613 |
| homeostatic | 9dpa | 159.5876849 | 157.8324953 | 158.7100901 | -0.012187967 |
| homeostatic | 9dpa | 29.14386284 | 27.41137385 | 28.27761835 | -0.088467322 |
| homeostatic | 9dpa | 38.64462943 | 41.11706077 | 39.8808451 | 0.08828773 |
| homeostatic | 9dpa | 36.94891311 | 36.98395769 | 36.9664354 | 0.007349163 |
| homeostatic | 9dpa | 60.76808661 | 62.09441374 | 61.43125017 | 0.029966543 |
| homeostatic | 9dpa | 24.76540304 | 25.81062605 | 25.28801454 | 0.058036625 |
| homeostatic | 9dpa | 3015.549347 | 3006.447192 | 3010.99827 | -0.00438232 |
| homeostatic | 9dpa | 63.63602434 | 66.92821501 | 65.28211968 | 0.073058887 |
| homeostatic | 9dpa | 639.8126045 | 637.913062 | 638.8628332 | -0.003646271 |
| homeostatic | 9dpa | 24.94379963 | 23.47758273 | 24.21069118 | -0.087451271 |
| homeostatic | 9dpa | 234.0032519 | 233.787709 | 233.8954804 | -0.005812314 |
| homeostatic | 9dpa | 64.89427859 | 66.93192423 | 65.91310141 | 0.044531979 |
| homeostatic | 9dpa | 34.49849944 | 32.4768605 | 33.48767997 | -0.087224794 |
| homeostatic | 9dpa | 94.1669405 | 92.28093202 | 93.22393626 | -0.028824691 |
| homeostatic | 9dpa | 39.74966658 | 41.0040228 | 40.37684469 | 0.043058165 |
| homeostatic | 9dpa | 44.28311205 | 43.97559263 | 44.12935234 | -0.011039158 |
| homeostatic | 9dpa | 197.4569374 | 199.1169792 | 198.2869583 | 0.00344114 |
| homeostatic | 9dpa | 13.60433145 | 14.31657132 | 13.96045138 | 0.075463199 |
| homeostatic | 9dpa | 31.42159391 | 32.62069087 | 32.02114239 | 0.056379297 |
| homeostatic | 9dpa | 29.46690953 | 28.00076248 | 28.73383601 | -0.072240786 |
| homeostatic | 9dpa | 40.01401191 | 37.66256344 | 38.83828768 | -0.086826269 |
| homeostatic | 9dpa | 3768.524841 | 3759.312206 | 3763.918523 | -0.003247269 |
| homeostatic | 9dpa | 88.70467011 | 83.54531795 | 86.12499403 | -0.086502272 |

| | | | | | |
|---|---|---|---|---|---|
| homeostatic | 9dpa | 108.6904103 | 111.9495389 | 110.3199746 | 0.043475715 |
| homeostatic | 9dpa | 19.43478307 | 18.73258213 | 19.0836826 | -0.05614103 |
| homeostatic | 9dpa | 195.7056618 | 196.6315729 | 196.1686174 | 0.003167707 |
| homeostatic | 9dpa | 324.2062272 | 320.1357942 | 322.1710107 | -0.019253952 |
| homeostatic | 9dpa | 141.3402671 | 143.0882483 | 142.2142577 | 0.015942549 |
| homeostatic | 9dpa | 74.30065552 | 74.82135575 | 74.56100563 | 0.010449976 |
| homeostatic | 9dpa | 39.92992114 | 40.38143795 | 40.15567954 | 0.020555827 |
| homeostatic | 9dpa | 32.8042558 | 32.33516144 | 32.56970862 | -0.018188625 |
| homeostatic | 9dpa | 22.05088162 | 21.59138355 | 21.82113258 | -0.023547759 |
| homeostatic | 9dpa | 35.17192086 | 35.8568479 | 35.51438438 | 0.028680674 |
| homeostatic | 9dpa | 185.8454223 | 185.2396236 | 185.5425229 | -0.006073985 |
| homeostatic | 9dpa | 38.94161468 | 38.21482438 | 38.57821953 | -0.02916847 |
| homeostatic | 9dpa | 23.88944476 | 25.36465127 | 24.62704801 | 0.085370135 |
| homeostatic | 9dpa | 170.8650347 | 172.3069211 | 171.5859779 | 0.006371471 |
| homeostatic | 9dpa | 2769.449013 | 2758.444685 | 2763.946849 | -0.005702538 |
| homeostatic | 9dpa | 66.08249087 | 66.65998192 | 66.37123639 | 0.008191 |
| homeostatic | 9dpa | 4971.171809 | 4952.496515 | 4961.834162 | -0.005534084 |
| homeostatic | 9dpa | 833.9947834 | 828.4399902 | 831.2173868 | -0.009379092 |
| homeostatic | 9dpa | 275.5374264 | 282.7694354 | 279.1534309 | 0.037055176 |
| homeostatic | 9dpa | 146.7556438 | 151.0279803 | 148.8918121 | 0.041858078 |
| homeostatic | 9dpa | 73.34253269 | 73.26621344 | 73.30437306 | -0.007014437 |
| homeostatic | 9dpa | 47.90746822 | 48.53774122 | 48.22260472 | 0.012097499 |
| homeostatic | 9dpa | 111.4466289 | 110.4496316 | 110.9481303 | -0.017011443 |
| homeostatic | 9dpa | 150.267614 | 149.4641824 | 149.8658982 | -0.010755864 |
| homeostatic | 9dpa | 16.48172757 | 17.29161456 | 16.88667107 | 0.070337308 |
| homeostatic | 9dpa | 16.25615905 | 15.67367618 | 15.96491761 | -0.056764127 |
| homeostatic | 9dpa | 214.2277114 | 213.7110833 | 213.9693974 | -0.003577726 |
| homeostatic | 9dpa | 855.6451773 | 857.45043 | 856.5478036 | 0.003174448 |
| homeostatic | 9dpa | 97.73545976 | 99.84804122 | 98.79175049 | 0.029974265 |
| homeostatic | 9dpa | 41.04084983 | 43.07189204 | 42.05637093 | 0.069171187 |
| homeostatic | 9dpa | 106.7824508 | 106.7380661 | 106.7602585 | -0.00596004 |
| homeostatic | 9dpa | 151.9176454 | 154.8757706 | 153.396708 | 0.027747165 |
| homeostatic | 9dpa | 31.06582837 | 29.9465792 | 30.50620379 | -0.053741121 |
| homeostatic | 9dpa | 23.43436513 | 22.3491772 | 22.89177116 | -0.069158226 |
| homeostatic | 9dpa | 69.89460523 | 67.24531048 | 68.56995785 | -0.05612159 |
| homeostatic | 9dpa | 26.90142971 | 28.47215288 | 27.6867913 | 0.08289667 |
| homeostatic | 9dpa | 92.99465127 | 92.50851617 | 92.75158372 | -0.004968121 |
| homeostatic | 9dpa | 162.1396174 | 163.3583796 | 162.7489985 | 0.004381726 |
| homeostatic | 9dpa | 829.4781653 | 834.8948617 | 832.1865135 | 0.008639582 |
| homeostatic | 9dpa | 191.7235551 | 191.0537009 | 191.388628 | -0.004918515 |
| homeostatic | 9dpa | 203.3652869 | 201.7235024 | 202.5443947 | -0.010728585 |
| homeostatic | 9dpa | 73.02756638 | 72.45813895 | 72.74285266 | -0.013112333 |
| homeostatic | 9dpa | 76.27800828 | 75.8575608 | 76.06778454 | -0.007903111 |
| homeostatic | 9dpa | 54.00573225 | 55.53382763 | 54.76977994 | 0.04032491 |
| homeostatic | 9dpa | 66.25343752 | 66.10240566 | 66.17792159 | -0.006621882 |

| | | | | | |
|---|---|---|---|---|---|
| homeostatic | 9dpa | 292.2704249 | 290.4275116 | 291.3489682 | -0.00868231 |
| homeostatic | 9dpa | 1578.768603 | 1581.037862 | 1579.903232 | 0.001918034 |
| homeostatic | 9dpa | 59.31114374 | 58.80845753 | 59.05980064 | -0.007513483 |
| homeostatic | 9dpa | 116.0701429 | 118.2930517 | 117.1815973 | 0.028131138 |
| homeostatic | 9dpa | 32.62970192 | 31.45460785 | 32.04215488 | -0.051365853 |
| homeostatic | 9dpa | 786.6753725 | 789.1309949 | 787.9031837 | 0.003108398 |
| homeostatic | 9dpa | 42.87013454 | 43.25676869 | 43.06345162 | 0.012101262 |
| homeostatic | 9dpa | 432.4700784 | 422.2026103 | 427.3363444 | -0.034506434 |
| homeostatic | 9dpa | 31.16279964 | 30.36908963 | 30.76594464 | -0.040219064 |
| homeostatic | 9dpa | 1373.974877 | 1377.887727 | 1375.931302 | 0.004570299 |
| homeostatic | 9dpa | 87.74541731 | 86.98187945 | 87.36364838 | -0.008701712 |
| homeostatic | 9dpa | 244.2625349 | 245.8221071 | 245.042321 | 0.007227447 |
| homeostatic | 9dpa | 25.62642744 | 26.7982077 | 26.21231757 | 0.066018996 |
| homeostatic | 9dpa | 76753.52187 | 76349.01546 | 76551.26867 | -0.007615286 |
| homeostatic | 9dpa | 485.8261971 | 487.425336 | 486.6257666 | 0.005931431 |
| homeostatic | 9dpa | 35.85783416 | 35.51474288 | 35.68628852 | -0.01214994 |
| homeostatic | 9dpa | 46.9560449 | 47.81722704 | 47.38663597 | 0.025222063 |
| homeostatic | 9dpa | 28.49568404 | 28.82402526 | 28.65985465 | 0.021295781 |
| homeostatic | 9dpa | 21.60193332 | 21.03813175 | 21.32003253 | -0.038038881 |
| homeostatic | 9dpa | 155.6721917 | 156.910567 | 156.2913793 | 0.006945267 |
| homeostatic | 9dpa | 30.7064648 | 30.67577775 | 30.69112127 | -0.012876544 |
| homeostatic | 9dpa | 192.4004859 | 191.568061 | 191.9842734 | -0.005924638 |
| homeostatic | 9dpa | 1354.09689 | 1350.443745 | 1352.270317 | -0.002474524 |
| homeostatic | 9dpa | 33.05642698 | 31.59358479 | 32.32500588 | -0.065762546 |
| homeostatic | 9dpa | 312.148895 | 315.5860464 | 313.8674707 | 0.014406907 |
| homeostatic | 9dpa | 37.81529738 | 37.16035466 | 37.48782602 | -0.016073422 |
| homeostatic | 9dpa | 331.9727412 | 329.7148775 | 330.8438093 | -0.009931233 |
| homeostatic | 9dpa | 43.82178947 | 46.24974585 | 45.03576766 | 0.078473632 |
| homeostatic | 9dpa | 22.55328546 | 21.74481731 | 22.14905139 | -0.049891609 |
| homeostatic | 9dpa | 16.04266521 | 16.83400595 | 16.43833558 | 0.066748986 |
| homeostatic | 9dpa | 250.0880812 | 248.4542612 | 249.2711712 | -0.006719679 |
| homeostatic | 9dpa | 2175.246595 | 2189.471558 | 2182.359076 | 0.009115107 |
| homeostatic | 9dpa | 171.5538779 | 172.5675352 | 172.0607066 | 0.002870151 |
| homeostatic | 9dpa | 38.82977159 | 40.59353147 | 39.71165153 | 0.064803245 |
| homeostatic | 9dpa | 214.4724625 | 215.0350958 | 214.7537792 | 0.004803699 |
| homeostatic | 9dpa | 489.018304 | 489.3771157 | 489.1977098 | 0.002834612 |
| homeostatic | 9dpa | 16601.58215 | 16547.25721 | 16574.41968 | -0.004611681 |
| homeostatic | 9dpa | 72.64762692 | 73.63353663 | 73.14058178 | 0.005713091 |
| homeostatic | 9dpa | 76.99745592 | 76.41913612 | 76.70829602 | -0.006881858 |
| homeostatic | 9dpa | 56.67051915 | 58.67609248 | 57.67330581 | 0.049832733 |
| homeostatic | 9dpa | 51.40089884 | 51.31122893 | 51.35606389 | 0.005245479 |
| homeostatic | 9dpa | 104.7461322 | 103.5403226 | 104.1432274 | -0.013912005 |
| homeostatic | 9dpa | 41.91085762 | 43.03869017 | 42.4747739 | 0.039190689 |
| homeostatic | 9dpa | 83.6135289 | 82.02894985 | 82.82123938 | -0.02645086 |
| homeostatic | 9dpa | 20.79407841 | 20.87160861 | 20.83284351 | 0.017628579 |

| | | | | | |
|---|---|---|---|---|---|
| homeostatic | 9dpa | 53.40464784 | 54.10198561 | 53.75331672 | 0.009634503 |
| homeostatic | 9dpa | 31.82313561 | 33.54628574 | 32.68471067 | 0.076240481 |
| homeostatic | 9dpa | 448.4060409 | 448.6448164 | 448.5254287 | -0.00283936 |
| homeostatic | 9dpa | 78.15833007 | 78.72743605 | 78.44288306 | 0.00560701 |
| homeostatic | 9dpa | 54.93990128 | 54.27216208 | 54.60603168 | -0.015772613 |
| homeostatic | 9dpa | 594.51718 | 595.5360529 | 595.0266165 | 0.00223765 |
| homeostatic | 9dpa | 24.42413714 | 23.35692647 | 23.89053181 | -0.064190876 |
| homeostatic | 9dpa | 53.20669062 | 52.57589292 | 52.89129177 | -0.019057345 |
| homeostatic | 9dpa | 343.6002054 | 345.7136496 | 344.6569275 | 0.009585865 |
| homeostatic | 9dpa | 48.95696949 | 49.28373469 | 49.12035209 | 0.014989925 |
| homeostatic | 9dpa | 41.36562429 | 40.81262635 | 41.08912532 | -0.015778801 |
| homeostatic | 9dpa | 402.0833802 | 405.8374391 | 403.9604097 | 0.013886294 |
| homeostatic | 9dpa | 103.2219208 | 102.8039113 | 103.0129161 | 0.00383147 |
| homeostatic | 9dpa | 15.30175378 | 16.10466794 | 15.70321086 | 0.075654701 |
| homeostatic | 9dpa | 87.13178016 | 86.94178931 | 87.03678473 | -0.007373209 |
| homeostatic | 9dpa | 604.7495592 | 602.2982425 | 603.5239009 | -0.003064202 |
| homeostatic | 9dpa | 5305.819292 | 5315.364527 | 5310.59191 | 0.002737679 |
| homeostatic | 9dpa | 20.71923808 | 21.19287735 | 20.95605771 | 0.023118081 |
| homeostatic | 9dpa | 53.90435056 | 53.28882055 | 53.59658556 | -0.010349577 |
| homeostatic | 9dpa | 48.57787156 | 49.89930945 | 49.23859051 | 0.038326589 |
| homeostatic | 9dpa | 13879.54096 | 13836.71091 | 13858.12593 | -0.004395963 |
| homeostatic | 9dpa | 18.26542834 | 18.88643004 | 18.57592919 | 0.04964693 |
| homeostatic | 9dpa | 2926.073411 | 2921.195121 | 2923.634266 | -0.002613036 |
| homeostatic | 9dpa | 79.36549041 | 78.46659204 | 78.91604123 | -0.003626092 |
| homeostatic | 9dpa | 511.1718913 | 509.5820552 | 510.3769733 | -0.006001426 |
| homeostatic | 9dpa | 32.10353054 | 31.90672492 | 32.00512773 | -0.015915211 |
| homeostatic | 9dpa | 718.1126616 | 721.3339596 | 719.7233106 | 0.005160906 |
| homeostatic | 9dpa | 74.08412198 | 71.5880275 | 72.83607474 | -0.049747298 |
| homeostatic | 9dpa | 54.37717729 | 53.86826853 | 54.12272291 | -0.013976968 |
| homeostatic | 9dpa | 18.99903246 | 19.44600067 | 19.22251656 | 0.035018571 |
| homeostatic | 9dpa | 334.1848724 | 334.70254 | 334.4437062 | 0.003196811 |
| homeostatic | 9dpa | 1405.66689 | 1406.941921 | 1406.304406 | 0.002566485 |
| homeostatic | 9dpa | 19928.08153 | 19859.19755 | 19893.63954 | -0.004959147 |
| homeostatic | 9dpa | 54.56696996 | 54.50410145 | 54.5355357 | -0.007128121 |
| homeostatic | 9dpa | 60.30616324 | 59.80548312 | 60.05582318 | -0.014376801 |
| homeostatic | 9dpa | 43.88316419 | 44.5612751 | 44.22221965 | 0.022997181 |
| homeostatic | 9dpa | 33.92176772 | 33.52214642 | 33.72195707 | -0.011933303 |
| homeostatic | 9dpa | 33.83372776 | 32.9756673 | 33.40469753 | -0.037878659 |
| homeostatic | 9dpa | 28.32879064 | 28.11475037 | 28.2217705 | -0.01287626 |
| homeostatic | 9dpa | 28.32879064 | 28.11475037 | 28.2217705 | -0.01287626 |
| homeostatic | 9dpa | 135.2675232 | 136.2172013 | 135.7423623 | 0.003034241 |
| homeostatic | 9dpa | 768.3283809 | 772.0818164 | 770.2050986 | 0.006638246 |
| homeostatic | 9dpa | 55.24729784 | 52.5377821 | 53.89253997 | -0.072466518 |
| homeostatic | 9dpa | 109.5311231 | 112.2480504 | 110.8895868 | 0.035770935 |
| homeostatic | 9dpa | 2560.463164 | 2550.375939 | 2555.419552 | -0.005921301 |

| | | | | | |
|---|---|---|---|---|---|
| homeostatic | 9dpa | 107.2324203 | 106.2133745 | 106.7228974 | -0.003204396 |
| homeostatic | 9dpa | 27.4789622 | 26.14232876 | 26.81064548 | -0.071888348 |
| homeostatic | 9dpa | 26.15610061 | 26.9627353 | 26.55941795 | 0.045351188 |
| homeostatic | 9dpa | 71.76329897 | 71.77439949 | 71.76884923 | -0.003743717 |
| homeostatic | 9dpa | 59.84006357 | 60.12145182 | 59.9807577 | 0.006247385 |
| homeostatic | 9dpa | 25.4182051 | 26.07023445 | 25.74421977 | 0.034121445 |
| homeostatic | 9dpa | 25.5638496 | 24.33286924 | 24.94835942 | -0.070845628 |
| homeostatic | 9dpa | 83.18843327 | 83.60125848 | 83.39484588 | 0.008680154 |
| homeostatic | 9dpa | 91.48391644 | 91.9801262 | 91.73202132 | 0.007673993 |
| homeostatic | 9dpa | 209.7446336 | 211.8326675 | 210.7886505 | 0.013142106 |
| homeostatic | 9dpa | 27.53435271 | 27.41735374 | 27.47585323 | -0.015773497 |
| homeostatic | 9dpa | 220.4625495 | 222.1826472 | 221.3225983 | 0.012450339 |
| homeostatic | 9dpa | 64.15857683 | 63.13733892 | 63.64795788 | -0.02179068 |
| homeostatic | 9dpa | 21.82405963 | 22.13485942 | 21.97945953 | 0.023534354 |
| homeostatic | 9dpa | 32.42764241 | 31.15355774 | 31.79060007 | -0.058434279 |
| homeostatic | 9dpa | 163.5331526 | 164.5590098 | 164.0460812 | 0.011040862 |
| homeostatic | 9dpa | 60.58400323 | 62.13939088 | 61.36169705 | 0.036048661 |
| homeostatic | 9dpa | 77.25733686 | 77.96694346 | 77.61214016 | 0.006250239 |
| homeostatic | 9dpa | 20.35642681 | 19.88132406 | 20.11887543 | -0.032688337 |
| homeostatic | 9dpa | 46.22378743 | 46.64276719 | 46.43327731 | 0.00753822 |
| homeostatic | 9dpa | 31.55662127 | 33.05938512 | 32.3080032 | 0.068164718 |
| homeostatic | 9dpa | 121.2745826 | 121.7901205 | 121.5323515 | 0.007750194 |
| homeostatic | 9dpa | 115.4019933 | 116.4691151 | 115.9355542 | 0.008842557 |
| homeostatic | 9dpa | 64.66844431 | 63.98722778 | 64.32783604 | -0.014453194 |
| homeostatic | 9dpa | 35.46371432 | 35.07345717 | 35.26858575 | -0.020009196 |
| homeostatic | 9dpa | 37.42112938 | 39.21608052 | 38.31860495 | 0.067674183 |
| homeostatic | 9dpa | 31.62022039 | 32.15193771 | 31.88607905 | 0.024748738 |
| homeostatic | 9dpa | 172.5561402 | 173.2778873 | 172.9170137 | 0.00672723 |
| homeostatic | 9dpa | 25.54178066 | 25.08365049 | 25.31271558 | -0.022466093 |
| homeostatic | 9dpa | 148.6692067 | 147.6736682 | 148.1714375 | -0.010702618 |
| homeostatic | 9dpa | 28.3746636 | 27.29557281 | 27.8351182 | -0.055248406 |
| homeostatic | 9dpa | 18.94193069 | 19.8730133 | 19.40747199 | 0.067387275 |
| homeostatic | 9dpa | 17.77386585 | 18.46231923 | 18.11809254 | 0.056462241 |
| homeostatic | 9dpa | 29.99556078 | 29.50918648 | 29.75237363 | -0.013919314 |
| homeostatic | 9dpa | 30.29198887 | 30.64331495 | 30.46765191 | 0.022577192 |
| homeostatic | 9dpa | 32.08719478 | 33.35672538 | 32.72196008 | 0.056061235 |
| homeostatic | 9dpa | 39.75418067 | 37.96302078 | 38.85860073 | -0.067097639 |
| homeostatic | 9dpa | 32.45330521 | 32.05614261 | 32.25472391 | -0.015376718 |
| homeostatic | 9dpa | 414.7276744 | 412.1685 | 413.4480872 | -0.010398786 |
| homeostatic | 9dpa | 31.38591036 | 30.99131246 | 31.18861141 | -0.008818091 |
| homeostatic | 9dpa | 3437.364008 | 3434.087711 | 3435.725859 | -0.001099043 |
| homeostatic | 9dpa | 63.17404729 | 63.40082261 | 63.28743495 | 0.006597659 |
| homeostatic | 9dpa | 457.5798651 | 458.3277761 | 457.9538206 | 0.004411387 |
| homeostatic | 9dpa | 2249.587562 | 2243.470157 | 2246.52886 | -0.003085218 |
| homeostatic | 9dpa | 50.28820928 | 51.0092439 | 50.64872659 | 0.017745477 |

| | | | | | |
|---|---|---|---|---|---|
| homeostatic | 9dpa | 91.56594352 | 92.29456113 | 91.93025232 | 0.009843314 |
| homeostatic | 9dpa | 175.3719038 | 176.4456398 | 175.9087718 | 0.008921758 |
| homeostatic | 9dpa | 94.0630228 | 95.60329919 | 94.83316099 | 0.023198898 |
| homeostatic | 9dpa | 46.49279719 | 46.20520444 | 46.34900081 | -0.015159271 |
| homeostatic | 9dpa | 49.86033749 | 51.18349405 | 50.52191577 | 0.036248351 |
| homeostatic | 9dpa | 22.8011716 | 23.85804761 | 23.32960961 | 0.064848861 |
| homeostatic | 9dpa | 44.60753471 | 43.60608678 | 44.10681074 | -0.031329295 |
| homeostatic | 9dpa | 15.82212669 | 15.21883652 | 15.5204816 | -0.055720917 |
| homeostatic | 9dpa | 41.94380461 | 41.64927516 | 41.79653988 | -0.012824626 |
| homeostatic | 9dpa | 45.92458574 | 44.64023129 | 45.28240852 | -0.041237952 |
| homeostatic | 9dpa | 144.8332842 | 145.5621362 | 145.1977102 | 0.008257593 |
| homeostatic | 9dpa | 1033.956619 | 1033.776434 | 1033.866527 | 0.001436007 |
| homeostatic | 9dpa | 428.5331261 | 415.8862242 | 422.2096752 | -0.043419305 |
| homeostatic | 9dpa | 29.43592335 | 29.2772413 | 29.35658232 | -0.011039998 |
| homeostatic | 9dpa | 161.8445979 | 162.2710516 | 162.0578248 | 0.006208329 |
| homeostatic | 9dpa | 34.09604326 | 33.56107634 | 33.8285598 | -0.021477369 |
| homeostatic | 9dpa | 48.68736471 | 50.10837133 | 49.39786802 | 0.04149686 |
| homeostatic | 9dpa | 87.19140448 | 88.55160891 | 87.8715067 | 0.02212963 |
| homeostatic | 9dpa | 67.37170624 | 68.01404068 | 67.69287346 | 0.012294292 |
| homeostatic | 9dpa | 26.58219949 | 27.5494876 | 27.06584355 | 0.053584061 |
| homeostatic | 9dpa | 197.0816814 | 198.9151477 | 197.9984145 | 0.011821239 |
| homeostatic | 9dpa | 42.37847338 | 43.36064737 | 42.86956038 | 0.031657273 |
| homeostatic | 9dpa | 19.42930434 | 19.77595866 | 19.6026315 | 0.031622906 |
| homeostatic | 9dpa | 35.19873993 | 35.15744826 | 35.17809409 | 0.008652389 |
| homeostatic | 9dpa | 13.29275195 | 13.8582271 | 13.57548952 | 0.063243165 |
| homeostatic | 9dpa | 74.13331522 | 74.92045554 | 74.52688538 | 0.007992503 |
| homeostatic | 9dpa | 41.43906571 | 41.85771705 | 41.64839138 | 0.006986672 |
| homeostatic | 9dpa | 41.43906571 | 41.85771705 | 41.64839138 | 0.006986672 |
| homeostatic | 9dpa | 41.43906571 | 41.85771705 | 41.64839138 | 0.006986672 |
| homeostatic | 9dpa | 36.62639392 | 37.35221252 | 36.98930322 | 0.017548151 |
| homeostatic | 9dpa | 33.89683193 | 35.10428368 | 34.50055781 | 0.051548725 |
| homeostatic | 9dpa | 63.15147498 | 64.58831726 | 63.86989612 | 0.031530495 |
| homeostatic | 9dpa | 65.64803715 | 66.65340803 | 66.15072259 | 0.023626555 |
| homeostatic | 9dpa | 38.2287442 | 36.61742458 | 37.42308439 | -0.062249349 |
| homeostatic | 9dpa | 204.7873196 | 205.0274608 | 204.9073902 | 0.003544724 |
| homeostatic | 9dpa | 148.2064014 | 148.3997333 | 148.3030674 | -0.005012287 |
| homeostatic | 9dpa | 16.11496719 | 16.72767261 | 16.4213199 | 0.052657974 |
| homeostatic | 9dpa | 145.3795845 | 145.6112143 | 145.4953994 | 0.005514474 |
| homeostatic | 9dpa | 1536.802723 | 1534.300315 | 1535.551519 | -0.001854438 |
| homeostatic | 9dpa | 44.92750942 | 45.61232388 | 45.26991665 | 0.006314005 |
| homeostatic | 9dpa | 145.7825351 | 144.5386702 | 145.1606027 | -0.011167961 |
| homeostatic | 9dpa | 17.64290003 | 17.2655832 | 17.45424162 | -0.031280046 |
| homeostatic | 9dpa | 4056.757885 | 4047.307464 | 4052.032675 | -0.003539263 |
| homeostatic | 9dpa | 29.99639619 | 30.4318557 | 30.21412594 | 0.018512397 |
| homeostatic | 9dpa | 58.52225896 | 58.77698481 | 58.64962188 | 0.004119173 |

| | | | | | |
|---|---|---|---|---|---|
| homeostatic | 9dpa | 23.40087193 | 23.75778607 | 23.579329 | 0.020151627 |
| homeostatic | 9dpa | 19.41480599 | 18.98665763 | 19.20073181 | -0.030991326 |
| homeostatic | 9dpa | 173.3077621 | 173.8271171 | 173.5674396 | 0.002382767 |
| homeostatic | 9dpa | 207.7973294 | 207.1712611 | 207.4842952 | -0.003973611 |
| homeostatic | 9dpa | 61.71710536 | 60.05109669 | 60.88410103 | -0.040304786 |
| homeostatic | 9dpa | 28.870006 | 28.49758241 | 28.6837942 | -0.021929827 |
| homeostatic | 9dpa | 41.99931377 | 41.53984225 | 41.76957801 | 0.006490489 |
| homeostatic | 9dpa | 222.1926648 | 222.6596872 | 222.426176 | 0.006076011 |
| homeostatic | 9dpa | 30266.80241 | 30375.9457 | 30321.37405 | 0.005169585 |
| homeostatic | 9dpa | 372.2343436 | 373.4875847 | 372.8609641 | 0.003401549 |
| homeostatic | 9dpa | 585.7699393 | 587.6751099 | 586.7225246 | 0.002297163 |
| homeostatic | 9dpa | 47.27289937 | 48.25559439 | 47.76424688 | 0.030051755 |
| homeostatic | 9dpa | 246.4169245 | 247.1044932 | 246.7607088 | 0.004593455 |
| homeostatic | 9dpa | 142.026072 | 143.1297452 | 142.5779086 | 0.004678626 |
| homeostatic | 9dpa | 183.0202523 | 183.876489 | 183.4483707 | 0.006187279 |
| homeostatic | 9dpa | 1577.836785 | 1573.092226 | 1575.464506 | -0.003328584 |
| homeostatic | 9dpa | 31.93100894 | 32.24127102 | 32.08613998 | 0.006964722 |
| homeostatic | 9dpa | 23.65401462 | 24.53602421 | 24.09501942 | 0.051251231 |
| homeostatic | 9dpa | 151.3687588 | 149.1025232 | 150.235641 | -0.021243669 |
| homeostatic | 9dpa | 25.99503 | 25.96762377 | 25.98132689 | -0.01500746 |
| homeostatic | 9dpa | 17.74939692 | 17.04842757 | 17.39891225 | -0.058330112 |
| homeostatic | 9dpa | 380.1252751 | 370.6395479 | 375.3824115 | -0.036463715 |
| homeostatic | 9dpa | 90.75763905 | 91.0676891 | 90.91266408 | 0.00390743 |
| homeostatic | 9dpa | 43.98728606 | 43.10892074 | 43.5481034 | -0.028604341 |
| homeostatic | 9dpa | 1168.262849 | 1171.283995 | 1169.773422 | 0.004188702 |
| homeostatic | 9dpa | 646.9458976 | 649.5959924 | 648.270945 | 0.004880596 |
| homeostatic | 9dpa | 296.9744605 | 296.8401298 | 296.9072951 | 0.002692623 |
| homeostatic | 9dpa | 94.78130966 | 95.14797961 | 94.96464464 | -0.003619787 |
| homeostatic | 9dpa | 45.80622164 | 45.5699812 | 45.68810142 | -0.009865994 |
| homeostatic | 9dpa | 5463.960693 | 5476.253365 | 5470.107029 | 0.003479938 |
| homeostatic | 9dpa | 11.17274359 | 10.7127349 | 10.94273924 | -0.057643538 |
| homeostatic | 9dpa | 43.92554162 | 42.46357973 | 43.19456068 | -0.04908722 |
| homeostatic | 9dpa | 132.1417284 | 130.3786145 | 131.2601714 | -0.020439616 |
| homeostatic | 9dpa | 347.2968496 | 349.3980371 | 348.3474433 | 0.005641971 |
| homeostatic | 9dpa | 15.23641016 | 14.64696983 | 14.94168999 | -0.057415481 |
| homeostatic | 9dpa | 408.4157552 | 409.9172204 | 409.1664878 | 0.00437263 |
| homeostatic | 9dpa | 690.8229211 | 687.4148549 | 689.118888 | -0.005998325 |
| homeostatic | 9dpa | 33.26202766 | 32.66496444 | 32.96349605 | -0.027238719 |
| homeostatic | 9dpa | 25.03259105 | 25.23558483 | 25.13408794 | 0.015106384 |
| homeostatic | 9dpa | 106.1559873 | 108.3639986 | 107.2599929 | 0.029273103 |
| homeostatic | 9dpa | 37.08639046 | 37.88211067 | 37.48425056 | 0.027961609 |
| homeostatic | 9dpa | 24.4471713 | 24.11323965 | 24.28020548 | -0.008284883 |
| homeostatic | 9dpa | 38.16834424 | 38.41116138 | 38.28975281 | 0.013019302 |
| homeostatic | 9dpa | 30.42974392 | 29.64201152 | 30.03587772 | -0.035789245 |
| homeostatic | 9dpa | 69.75217943 | 70.25719498 | 70.0046872 | 0.008316715 |

| | | | | | |
|---|---|---|---|---|---|
| homeostatic | 9dpa | 169.2549293 | 168.7982251 | 169.0265772 | -0.006863313 |
| homeostatic | 9dpa | 35.38020054 | 34.28762632 | 34.83391343 | -0.04609551 |
| homeostatic | 9dpa | 188.147119 | 185.3759663 | 186.7615427 | -0.022157697 |
| homeostatic | 9dpa | 175.3663504 | 176.4981182 | 175.9322343 | 0.008417124 |
| homeostatic | 9dpa | 42.69971421 | 41.10601211 | 41.90286316 | -0.054705101 |
| homeostatic | 9dpa | 29.77213462 | 30.74828927 | 30.26021194 | 0.045632993 |
| homeostatic | 9dpa | 63.54977377 | 61.98017655 | 62.76497516 | -0.035554456 |
| homeostatic | 9dpa | 37.28052655 | 37.59232119 | 37.43642387 | 0.01208046 |
| homeostatic | 9dpa | 41.53846564 | 42.12954457 | 41.83400511 | 0.018366697 |
| homeostatic | 9dpa | 29.33479316 | 30.0941379 | 29.71446553 | 0.035677507 |
| homeostatic | 9dpa | 99.47295471 | 99.03398784 | 99.25347128 | -0.004692173 |
| homeostatic | 9dpa | 27.03789875 | 27.297599 | 27.16774888 | 0.017759647 |
| homeostatic | 9dpa | 33.43221703 | 34.20520207 | 33.81870955 | 0.035059344 |
| homeostatic | 9dpa | 35.71565066 | 36.59990815 | 36.1577794 | 0.035429515 |
| homeostatic | 9dpa | 200.0145291 | 200.167565 | 200.091047 | 0.002709147 |
| homeostatic | 9dpa | 21.09999974 | 20.77194046 | 20.9359701 | -0.010899665 |
| homeostatic | 9dpa | 52.78274241 | 53.49987173 | 53.14130707 | 0.018368467 |
| homeostatic | 9dpa | 66.47048631 | 65.83314339 | 66.15181485 | -0.01210655 |
| homeostatic | 9dpa | 244.4994069 | 243.5845185 | 244.0419627 | -0.006215199 |
| homeostatic | 9dpa | 44.44986879 | 43.10409992 | 43.77698435 | -0.043513311 |
| homeostatic | 9dpa | 25.84925199 | 26.48372714 | 26.16648956 | 0.03610495 |
| homeostatic | 9dpa | 48.51165363 | 48.3824083 | 48.44703096 | 0.008985182 |
| homeostatic | 9dpa | 62.4698824 | 63.98546299 | 63.2276727 | 0.034034532 |
| homeostatic | 9dpa | 43.62670146 | 44.30795456 | 43.96732801 | 0.019868167 |
| homeostatic | 9dpa | 41.23204925 | 41.10968069 | 41.17086497 | -0.003825827 |
| homeostatic | 9dpa | 132.018945 | 132.0853334 | 132.0521392 | -0.002496829 |
| homeostatic | 9dpa | 272.9320729 | 272.9256964 | 272.9288847 | 0.001913115 |
| homeostatic | 9dpa | 24.9343349 | 24.69861687 | 24.81647588 | -0.010500418 |
| homeostatic | 9dpa | 1431.514481 | 1427.586268 | 1429.550374 | -0.003265511 |
| homeostatic | 9dpa | 76.08208115 | 74.69944449 | 75.39076282 | -0.025395561 |
| homeostatic | 9dpa | 52.63543694 | 53.57271492 | 53.10407593 | 0.025998387 |
| homeostatic | 9dpa | 94.97637949 | 95.26128202 | 95.11883075 | 0.003022085 |
| homeostatic | 9dpa | 46.58495881 | 45.92608716 | 46.25552298 | -0.019015235 |
| homeostatic | 9dpa | 32.3024621 | 32.20458669 | 32.25352439 | 0.007861584 |
| homeostatic | 9dpa | 478.554736 | 479.456667 | 479.0057015 | 0.001900077 |
| homeostatic | 9dpa | 531.1919463 | 529.3440269 | 530.2679866 | -0.004131786 |
| homeostatic | 9dpa | 35.60762968 | 35.4207219 | 35.51417579 | -0.011798982 |
| homeostatic | 9dpa | 52.03339332 | 50.52765928 | 51.2805263 | -0.042852221 |
| homeostatic | 9dpa | 219.32766 | 217.8366599 | 218.5821599 | -0.008451067 |
| homeostatic | 9dpa | 39.04613222 | 39.26470418 | 39.1554182 | -0.004215773 |
| homeostatic | 9dpa | 68.17165104 | 68.77405982 | 68.47285543 | 0.012523157 |
| homeostatic | 9dpa | 206.1361824 | 206.782777 | 206.4594797 | 0.004278923 |
| homeostatic | 9dpa | 196.739463 | 194.4145427 | 195.5770029 | -0.017583565 |
| homeostatic | 9dpa | 31.15993497 | 30.06841289 | 30.61417393 | -0.050460884 |
| homeostatic | 9dpa | 146.5235935 | 145.7455551 | 146.1345743 | -0.008418461 |

| | | | | | |
|---|---|---|---|---|---|
| homeostatic | 9dpa | 146.5235935 | 145.7455551 | 146.1345743 | -0.008418461 |
| homeostatic | 9dpa | 156.2564134 | 156.2864837 | 156.2714486 | 0.00565715 |
| homeostatic | 9dpa | 30.61020095 | 31.3182931 | 30.96424702 | 0.032819173 |
| homeostatic | 9dpa | 285.663982 | 286.1600403 | 285.9120111 | -0.00220691 |
| homeostatic | 9dpa | 2200.885585 | 2196.960083 | 2198.922834 | -0.002382603 |
| homeostatic | 9dpa | 474.4935005 | 475.9911071 | 475.2423038 | 0.002562733 |
| homeostatic | 9dpa | 21.4253633 | 20.80463124 | 21.11499727 | -0.041307933 |
| homeostatic | 9dpa | 102.6137333 | 101.9799851 | 102.2968592 | -0.006134036 |
| homeostatic | 9dpa | 148.7273101 | 148.0276134 | 148.3774617 | -0.006620854 |
| homeostatic | 9dpa | 13.7312615 | 14.19216028 | 13.96171089 | 0.049646935 |
| homeostatic | 9dpa | 21.38185265 | 21.8766124 | 21.62923252 | 0.032036682 |
| homeostatic | 9dpa | 73.77287422 | 73.1285444 | 73.45070931 | -0.004623142 |
| homeostatic | 9dpa | 11.5562984 | 11.16759675 | 11.36194758 | -0.04930874 |
| homeostatic | 9dpa | 191.012126 | 190.8054407 | 190.9087834 | 0.002342 |
| homeostatic | 9dpa | 30.41569536 | 30.05358294 | 30.23463915 | -0.018989467 |
| homeostatic | 9dpa | 45.26854346 | 44.69073282 | 44.97963814 | -0.018415402 |
| homeostatic | 9dpa | 80.51936239 | 80.71628366 | 80.61782303 | -0.004813257 |
| homeostatic | 9dpa | 80.51936239 | 80.71628366 | 80.61782303 | -0.004813257 |
| homeostatic | 9dpa | 80.51936239 | 80.71628366 | 80.61782303 | -0.004813257 |
| homeostatic | 9dpa | 80.51936239 | 80.71628366 | 80.61782303 | -0.004813257 |
| homeostatic | 9dpa | 16.01266368 | 16.52969256 | 16.27117812 | 0.048789903 |
| homeostatic | 9dpa | 20.10950171 | 20.51268714 | 20.31109442 | 0.024536713 |
| homeostatic | 9dpa | 14.43194719 | 13.98004369 | 14.20599544 | -0.048763852 |
| homeostatic | 9dpa | 22.81782833 | 23.11494776 | 22.96638805 | 0.018589174 |
| homeostatic | 9dpa | 73.82115129 | 72.57494963 | 73.19805046 | -0.025006402 |
| homeostatic | 9dpa | 640.5064488 | 638.7767711 | 639.6416099 | -0.001924826 |
| homeostatic | 9dpa | 109.3373275 | 109.5970874 | 109.4672074 | -0.003096444 |
| homeostatic | 9dpa | 1318.164018 | 1317.722084 | 1317.943051 | 0.001816692 |
| homeostatic | 9dpa | 61.64499982 | 61.54527857 | 61.59513919 | -0.003902556 |
| homeostatic | 9dpa | 67.46548692 | 66.65265951 | 67.05907321 | -0.019313373 |
| homeostatic | 9dpa | 323.087879 | 320.7056645 | 321.8967718 | -0.010181262 |
| homeostatic | 9dpa | 262.848131 | 264.0764533 | 263.4622922 | 0.004726659 |
| homeostatic | 9dpa | 262.848131 | 264.0764533 | 263.4622922 | 0.004726659 |
| homeostatic | 9dpa | 46.34743329 | 47.04479042 | 46.69611185 | 0.006249602 |
| homeostatic | 9dpa | 31.22018564 | 30.38420638 | 30.80219601 | -0.040063318 |
| homeostatic | 9dpa | 55.34327904 | 55.91259393 | 55.62793648 | 0.015403638 |
| homeostatic | 9dpa | 55.34327904 | 55.91259393 | 55.62793648 | 0.015403638 |
| homeostatic | 9dpa | 13.5112248 | 13.07325447 | 13.29223963 | -0.047653814 |
| homeostatic | 9dpa | 58.16724281 | 57.74761299 | 57.9574279 | -0.005525046 |
| homeostatic | 9dpa | 330.1109625 | 331.0879674 | 330.5994649 | 0.005923717 |
| homeostatic | 9dpa | 32.66173967 | 32.95603353 | 32.8088866 | 0.011319487 |
| homeostatic | 9dpa | 89.92140768 | 90.23921578 | 90.08031173 | 0.008373247 |
| homeostatic | 9dpa | 258.444158 | 256.7435132 | 257.5938356 | -0.009216766 |
| homeostatic | 9dpa | 27.7503175 | 27.27719993 | 27.51375872 | -0.023616068 |
| homeostatic | 9dpa | 69.20009246 | 69.52446216 | 69.36227731 | 0.009894888 |

| | | | | | |
|---|---|---|---|---|---|
| homeostatic | 9dpa | 221.559788 | 222.914248 | 222.237018 | 0.008940286 |
| homeostatic | 9dpa | 84.3588274 | 84.73506716 | 84.54694728 | 0.007285202 |
| homeostatic | 9dpa | 54.77844153 | 54.65145333 | 54.71494743 | 0.005829571 |
| homeostatic | 9dpa | 63.97296812 | 64.42235696 | 64.19766254 | 0.003104825 |
| homeostatic | 9dpa | 24.56536579 | 25.22638174 | 24.89587377 | 0.038472207 |
| homeostatic | 9dpa | 80.34939073 | 80.42202829 | 80.38570951 | -0.005318609 |
| homeostatic | 9dpa | 60.70756029 | 60.37972061 | 60.54364045 | -0.011589728 |
| homeostatic | 9dpa | 114.2358124 | 113.9712215 | 114.103517 | -0.008239234 |
| homeostatic | 9dpa | 116.8178783 | 117.5073905 | 117.1626344 | 0.003007382 |
| homeostatic | 9dpa | 95.87038889 | 94.88520122 | 95.37779506 | -0.016263266 |
| homeostatic | 9dpa | 174.0705763 | 174.3175505 | 174.1940634 | 0.002974815 |
| homeostatic | 9dpa | 583.2217163 | 585.8271082 | 584.5244122 | 0.005051036 |
| homeostatic | 9dpa | 36.68235521 | 36.45547265 | 36.56891393 | -0.004034007 |
| homeostatic | 9dpa | 46.58742928 | 46.03690364 | 46.31216646 | -0.004594103 |
| homeostatic | 9dpa | 72.80614582 | 73.15070873 | 72.97842727 | 0.006144049 |
| homeostatic | 9dpa | 23.34316278 | 22.72057513 | 23.03186895 | -0.037903467 |
| homeostatic | 9dpa | 150.9518781 | 150.2979973 | 150.6249377 | -0.003484507 |
| homeostatic | 9dpa | 43.00787782 | 43.47259776 | 43.24023779 | 0.015889694 |
| homeostatic | 9dpa | 82.89238974 | 83.48184142 | 83.18711558 | 0.008847506 |
| homeostatic | 9dpa | 31.84166785 | 32.27458465 | 32.05812625 | 0.021631989 |
| homeostatic | 9dpa | 121.9728702 | 121.5861422 | 121.7795062 | -0.004846293 |
| homeostatic | 9dpa | 26.83790967 | 26.29914502 | 26.56852735 | -0.0286289 |
| homeostatic | 9dpa | 352.0429487 | 353.4104338 | 352.7266912 | 0.002001452 |
| homeostatic | 9dpa | 31.02036358 | 31.1820374 | 31.10120049 | -0.005756558 |
| homeostatic | 9dpa | 866.0955219 | 867.1491454 | 866.6223336 | 0.002555378 |
| homeostatic | 9dpa | 26.79902222 | 27.2551041 | 27.02706316 | 0.005542284 |
| homeostatic | 9dpa | 254.1686797 | 255.7429393 | 254.9558095 | 0.001850281 |
| homeostatic | 9dpa | 75.10266099 | 74.50343599 | 74.80304849 | -0.012117489 |
| homeostatic | 9dpa | 39.05860636 | 39.01251043 | 39.03555839 | -0.004522151 |
| homeostatic | 9dpa | 122.8635788 | 124.1816252 | 123.522602 | 0.015883339 |
| homeostatic | 9dpa | 19.84392739 | 20.37568945 | 20.10980842 | 0.036760129 |
| homeostatic | 9dpa | 28.27558194 | 28.25493377 | 28.26525785 | -0.01031067 |
| homeostatic | 9dpa | 520.4591292 | 519.4818519 | 519.9704906 | -0.001533159 |
| homeostatic | 9dpa | 375.009909 | 373.8467011 | 374.4283051 | -0.004405708 |
| homeostatic | 9dpa | 197.215449 | 196.0834522 | 196.6494506 | -0.001738529 |
| homeostatic | 9dpa | 193.40221 | 191.4018807 | 192.4020454 | -0.01498801 |
| homeostatic | 9dpa | 21.3498571 | 20.97799826 | 21.16392768 | -0.027015665 |
| homeostatic | 9dpa | 107.5823166 | 107.4368753 | 107.509596 | -0.004615196 |
| homeostatic | 9dpa | 54.76824464 | 54.26335228 | 54.51579846 | -0.015344952 |
| homeostatic | 9dpa | 137.5471112 | 137.9886707 | 137.767891 | -0.003285419 |
| homeostatic | 9dpa | 408.7118979 | 408.2103872 | 408.4611426 | 0.00121156 |
| homeostatic | 9dpa | 53.85076319 | 53.08373683 | 53.46725001 | -0.021448584 |
| homeostatic | 9dpa | 27.18260393 | 27.49065286 | 27.33662839 | 0.012999943 |
| homeostatic | 9dpa | 546.0753388 | 544.5113717 | 545.2933553 | -0.001673372 |
| homeostatic | 9dpa | 76.72894366 | 75.56377053 | 76.14635709 | -0.021133635 |

| | | | | | |
|---|---|---|---|---|---|
| homeostatic | 9dpa | 51.03431226 | 51.54209933 | 51.2882058 | 0.008334456 |
| homeostatic | 9dpa | 217.6221183 | 217.4593135 | 217.5407159 | -0.001776839 |
| homeostatic | 9dpa | 686.167294 | 684.2195332 | 685.1934136 | -0.001126727 |
| homeostatic | 9dpa | 57.9423679 | 56.33639458 | 57.13938124 | -0.040588015 |
| homeostatic | 9dpa | 42.22724337 | 42.68524726 | 42.45624532 | 0.007302285 |
| homeostatic | 9dpa | 95.95617545 | 97.38493936 | 96.67055741 | 0.02155838 |
| homeostatic | 9dpa | 95.95617545 | 97.38493936 | 96.67055741 | 0.02155838 |
| homeostatic | 9dpa | 26.20983722 | 26.05946563 | 26.13465143 | 0.00721662 |
| homeostatic | 9dpa | 19.17502624 | 19.6008314 | 19.38792882 | 0.034279846 |
| homeostatic | 9dpa | 54.95777437 | 53.98296388 | 54.47036913 | -0.026369199 |
| homeostatic | 9dpa | 36.01823156 | 36.1833922 | 36.10081188 | -0.005431867 |
| homeostatic | 9dpa | 71.27351149 | 71.41475066 | 71.34413108 | 0.003973762 |
| homeostatic | 9dpa | 54.71329449 | 54.69555303 | 54.70442376 | -0.006985414 |
| homeostatic | 9dpa | 32.07514836 | 32.08279782 | 32.07897309 | 0.003991408 |
| homeostatic | 9dpa | 31.87403781 | 31.50755586 | 31.69079683 | -0.012635207 |
| homeostatic | 9dpa | 87.03767186 | 88.23617653 | 87.6369242 | 0.019700899 |
| homeostatic | 9dpa | 23.43142345 | 24.0127566 | 23.72209002 | 0.033508273 |
| homeostatic | 9dpa | 65.36180714 | 65.0384303 | 65.20011872 | -0.008025877 |
| homeostatic | 9dpa | 280.2876193 | 281.6110826 | 280.949351 | 0.007832134 |
| homeostatic | 9dpa | 20.15706754 | 19.92028712 | 20.03867733 | -0.020155699 |
| homeostatic | 9dpa | 144.5888417 | 144.5926161 | 144.5907289 | 0.002712276 |
| homeostatic | 9dpa | 62.13641724 | 61.04380705 | 61.59011215 | -0.025607758 |
| homeostatic | 9dpa | 73.61578945 | 72.98809394 | 73.3019417 | -0.008548012 |
| homeostatic | 9dpa | 96.65245402 | 97.5965636 | 97.12450881 | 0.013942421 |
| homeostatic | 9dpa | 232.9094774 | 232.3319826 | 232.62073 | -0.004096532 |
| homeostatic | 9dpa | 21.83518753 | 21.2617304 | 21.54845896 | -0.038593489 |
| homeostatic | 9dpa | 191.6239724 | 192.5114173 | 192.0676949 | 0.00248414 |
| homeostatic | 9dpa | 253.3070506 | 253.8855708 | 253.5963107 | 0.002769423 |
| homeostatic | 9dpa | 77.73582742 | 76.70711558 | 77.2214715 | -0.019488425 |
| homeostatic | 9dpa | 31.93694505 | 32.27107235 | 32.1040087 | 0.013017729 |
| homeostatic | 9dpa | 19.29217369 | 19.14740179 | 19.21978774 | -0.014081106 |
| homeostatic | 9dpa | 14.09485607 | 13.75191936 | 13.92338772 | -0.038144463 |
| homeostatic | 9dpa | 242.9966018 | 243.5456419 | 243.2711219 | 0.004919767 |
| homeostatic | 9dpa | 45.4752814 | 46.21439916 | 45.84484028 | 0.024258663 |
| homeostatic | 9dpa | 24.23288209 | 24.64361227 | 24.43824718 | 0.024735211 |
| homeostatic | 9dpa | 379.6274051 | 379.5408596 | 379.5841323 | 0.001056337 |
| homeostatic | 9dpa | 114.7214101 | 115.3745685 | 115.0479893 | 0.002227829 |
| homeostatic | 9dpa | 30.89338696 | 30.1092174 | 30.50130218 | -0.037629909 |
| homeostatic | 9dpa | 81.64232601 | 82.68232646 | 82.16232624 | 0.01858368 |
| homeostatic | 9dpa | 21.12993539 | 20.88330748 | 21.00662144 | -0.019014112 |
| homeostatic | 9dpa | 140.2605958 | 139.8831565 | 140.0718762 | -0.006402126 |
| homeostatic | 9dpa | 219.4185873 | 219.3742192 | 219.3964033 | -0.00178169 |
| homeostatic | 9dpa | 49.07987843 | 48.42059928 | 48.75023886 | -0.018517153 |
| homeostatic | 9dpa | 21.88629743 | 22.37450882 | 22.13040312 | 0.031057737 |
| homeostatic | 9dpa | 2945.330246 | 2947.619946 | 2946.475096 | 0.001748296 |

| | | | | | |
|---|---|---|---|---|---|
| homeostatic | 9dpa | 26.850561 | 27.18567844 | 27.01811972 | 0.018319681 |
| homeostatic | 9dpa | 5048.432362 | 5053.533125 | 5050.982744 | 0.001143862 |
| homeostatic | 9dpa | 293.0724778 | 292.5941583 | 292.8333181 | -0.003523599 |
| homeostatic | 9dpa | 23.69986761 | 24.21542059 | 23.9576441 | 0.030836553 |
| homeostatic | 9dpa | 225.1223605 | 226.7144932 | 225.9184268 | 0.008737319 |
| homeostatic | 9dpa | 61.4226353 | 62.06279593 | 61.74271561 | 0.014411755 |
| homeostatic | 9dpa | 51.96415358 | 51.77742403 | 51.8707888 | -0.003150897 |
| homeostatic | 9dpa | 686.3590144 | 684.168989 | 685.2640017 | 0.000810528 |
| homeostatic | 9dpa | 49.25844125 | 48.92121264 | 49.08982694 | -0.008048184 |
| homeostatic | 9dpa | 34.66183504 | 35.53326239 | 35.09754872 | 0.035446483 |
| homeostatic | 9dpa | 52.10794741 | 52.5109601 | 52.30945376 | 0.006571562 |
| homeostatic | 9dpa | 78.8000992 | 78.08214631 | 78.44112276 | -0.011853333 |
| homeostatic | 9dpa | 53.03469363 | 52.75729367 | 52.89599365 | -0.005748433 |
| homeostatic | 9dpa | 36.56597946 | 36.00291395 | 36.2844467 | -0.022472947 |
| homeostatic | 9dpa | 260.3242066 | 261.0876163 | 260.7059114 | 0.003957043 |
| homeostatic | 9dpa | 187.4198571 | 186.9943889 | 187.207123 | -0.002412916 |
| homeostatic | 9dpa | 28.86389438 | 28.31577407 | 28.58983423 | -0.029572102 |
| homeostatic | 9dpa | 16.73323231 | 16.5044058 | 16.61881906 | -0.017554457 |
| homeostatic | 9dpa | 16.73206405 | 16.40691764 | 16.56949084 | -0.029813042 |
| homeostatic | 9dpa | 28.93422533 | 28.27104775 | 28.60263654 | -0.034020541 |
| homeostatic | 9dpa | 13.6391763 | 13.90574986 | 13.77246308 | 0.029284454 |
| homeostatic | 9dpa | 147.390973 | 148.1678187 | 147.7793959 | 0.005492277 |
| homeostatic | 9dpa | 147.390973 | 148.1678187 | 147.7793959 | 0.005492277 |
| homeostatic | 9dpa | 147.390973 | 148.1678187 | 147.7793959 | 0.005492277 |
| homeostatic | 9dpa | 147.390973 | 148.1678187 | 147.7793959 | 0.005492277 |
| homeostatic | 9dpa | 11275.5386 | 11286.10625 | 11280.82243 | 0.001537094 |
| homeostatic | 9dpa | 174.6394339 | 175.2363016 | 174.9378677 | -0.001714912 |
| homeostatic | 9dpa | 821.1494076 | 820.0875978 | 820.6185027 | -0.001674569 |
| homeostatic | 9dpa | 34.51364054 | 34.68808799 | 34.60086427 | 0.006368395 |
| homeostatic | 9dpa | 64.43814906 | 65.95485255 | 65.1965008 | 0.033291604 |
| homeostatic | 9dpa | 2081.999902 | 2080.07071 | 2081.035306 | -0.001516745 |
| homeostatic | 9dpa | 116.7492659 | 115.3970663 | 116.0731661 | -0.016750157 |
| homeostatic | 9dpa | 62.68877061 | 61.50671727 | 62.09774394 | -0.028088908 |
| homeostatic | 9dpa | 45.23272427 | 45.12879069 | 45.18075748 | -0.006489848 |
| homeostatic | 9dpa | 67.08716582 | 66.37566518 | 66.7314155 | -0.016409834 |
| homeostatic | 9dpa | 58.04416691 | 57.5511655 | 57.79766621 | -0.006924021 |
| homeostatic | 9dpa | 2714.0988 | 2725.284708 | 2719.691754 | 0.005730122 |
| homeostatic | 9dpa | 22.37312021 | 22.48017081 | 22.42664551 | 0.010934379 |
| homeostatic | 9dpa | 19.90395376 | 19.61889391 | 19.76142384 | -0.01206812 |
| homeostatic | 9dpa | 105.4265445 | 105.0627334 | 105.2446389 | 0.002580715 |
| homeostatic | 9dpa | 24.04658068 | 24.3787566 | 24.21266864 | 0.020783109 |
| homeostatic | 9dpa | 132.8228462 | 132.9666198 | 132.894733 | 0.003554562 |
| homeostatic | 9dpa | 132.8228462 | 132.9666198 | 132.894733 | 0.003554562 |
| homeostatic | 9dpa | 14.83925062 | 14.58610317 | 14.7126769 | -0.027558008 |
| homeostatic | 9dpa | 434.7332559 | 430.6093789 | 432.6713174 | -0.013290315 |

| | | | | | |
|---|---|---|---|---|---|
| homeostatic | 9dpa | 66.11602145 | 66.88659312 | 66.50130728 | 0.015793058 |
| homeostatic | 9dpa | 45.78377274 | 45.71958844 | 45.75168059 | -0.003960326 |
| homeostatic | 9dpa | 40.15937755 | 40.91227157 | 40.53582456 | 0.026325021 |
| homeostatic | 9dpa | 15.58987477 | 15.25213021 | 15.42100249 | -0.031700119 |
| homeostatic | 9dpa | 258.7151116 | 258.8247008 | 258.7699062 | 0.002575644 |
| homeostatic | 9dpa | 237.3567245 | 238.5433395 | 237.950032 | 0.004295807 |
| homeostatic | 9dpa | 180.2339441 | 179.5117163 | 179.8728302 | -0.004909879 |
| homeostatic | 9dpa | 97.99871935 | 98.00463657 | 98.00167796 | -0.001690976 |
| homeostatic | 9dpa | 56.58517768 | 56.75512898 | 56.67015333 | -0.004268897 |
| homeostatic | 9dpa | 149.6661735 | 150.7699092 | 150.2180413 | 0.010738414 |
| homeostatic | 9dpa | 67.27054809 | 67.83250284 | 67.55152546 | 0.007898454 |
| homeostatic | 9dpa | 271.0557874 | 270.6344158 | 270.8451016 | -0.00204811 |
| homeostatic | 9dpa | 65.6640052 | 65.44204632 | 65.55302576 | 0.003487297 |
| homeostatic | 9dpa | 99.97892718 | 101.0902125 | 100.5345698 | 0.015558762 |
| homeostatic | 9dpa | 62.87205452 | 62.4899933 | 62.68102391 | -0.00540803 |
| homeostatic | 9dpa | 31.88402281 | 32.11844349 | 32.00123315 | 0.01080119 |
| homeostatic | 9dpa | 232.6394119 | 232.8741267 | 232.7567693 | 0.00351719 |
| homeostatic | 9dpa | 277.2489724 | 277.7944045 | 277.5216885 | 0.003257176 |
| homeostatic | 9dpa | 32.94901213 | 33.43571761 | 33.19236487 | 0.020248861 |
| homeostatic | 9dpa | 59.13584088 | 58.79437739 | 58.96510914 | -0.01004841 |
| homeostatic | 9dpa | 92.67095877 | 93.3356908 | 93.00332478 | 0.011846654 |
| homeostatic | 9dpa | 56.18612192 | 56.1835077 | 56.18481481 | -0.005757527 |
| homeostatic | 9dpa | 25.97981794 | 26.18010575 | 26.07996185 | 0.014459541 |
| homeostatic | 9dpa | 31.98784065 | 31.54308568 | 31.76546317 | -0.020410277 |
| homeostatic | 9dpa | 24.3449724 | 24.52616267 | 24.43556753 | 0.004943548 |
| homeostatic | 9dpa | 60.29429055 | 60.44081937 | 60.36755496 | 0.005863524 |
| homeostatic | 9dpa | 45.14910371 | 44.51930145 | 44.83420258 | -0.019346004 |
| homeostatic | 9dpa | 22.2491435 | 22.6739806 | 22.46156205 | 0.024971081 |
| homeostatic | 9dpa | 157.4584686 | 157.6768437 | 157.5676561 | 0.000952969 |
| homeostatic | 9dpa | 247.1609239 | 246.0917085 | 246.6263162 | -0.005884518 |
| homeostatic | 9dpa | 40.28379639 | 41.10601211 | 40.69490425 | 0.028920974 |
| homeostatic | 9dpa | 440.7628929 | 441.2580403 | 441.0104666 | -0.000816605 |
| homeostatic | 9dpa | 26.12275383 | 25.70270533 | 25.91272958 | -0.024205131 |
| homeostatic | 9dpa | 33.62461215 | 33.3253296 | 33.47497087 | -0.010958479 |
| homeostatic | 9dpa | 1374.057881 | 1378.981803 | 1376.519842 | 0.004953062 |
| homeostatic | 9dpa | 42.44232041 | 42.77359997 | 42.60796019 | 0.014266569 |
| homeostatic | 9dpa | 85.12212913 | 85.84543878 | 85.48378396 | 0.010715601 |
| homeostatic | 9dpa | 836.7329544 | 837.4071596 | 837.070057 | 0.001805685 |
| homeostatic | 9dpa | 183.2225428 | 183.7154982 | 183.4690205 | 0.002948897 |
| homeostatic | 9dpa | 32.51296563 | 32.77968862 | 32.64632712 | 0.013836772 |
| homeostatic | 9dpa | 43.82178947 | 44.52248069 | 44.17213508 | 0.022536412 |
| homeostatic | 9dpa | 18.6681482 | 18.84756501 | 18.75785661 | 0.017576135 |
| homeostatic | 9dpa | 64.13204931 | 63.80067279 | 63.96636105 | -0.00163343 |
| homeostatic | 9dpa | 71.1130751 | 71.81770335 | 71.46538922 | 0.01323159 |
| homeostatic | 9dpa | 65.92217459 | 67.1205698 | 66.52137219 | 0.026662222 |

| | | | | | |
|---|---|---|---|---|---|
| homeostatic | 9dpa | 289.9205039 | 289.029564 | 289.4750339 | -0.001348019 |
| homeostatic | 9dpa | 160.1113505 | 160.5574508 | 160.3344007 | 0.0047867 |
| homeostatic | 9dpa | 53.08519743 | 53.11937313 | 53.10228528 | 0.003089093 |
| homeostatic | 9dpa | 30.90351727 | 30.90908019 | 30.90629873 | 0.00786595 |
| homeostatic | 9dpa | 27.07689977 | 26.9142405 | 26.99557013 | -0.010125425 |
| homeostatic | 9dpa | 89.15813131 | 88.79834236 | 88.97823683 | -0.004850978 |
| homeostatic | 9dpa | 247.3507345 | 247.4393945 | 247.3950645 | 0.001627485 |
| homeostatic | 9dpa | 21.3471468 | 21.7342133 | 21.54068005 | 0.025604626 |
| homeostatic | 9dpa | 82.50382476 | 83.42674106 | 82.96528291 | 0.016644006 |
| homeostatic | 9dpa | 43.74660632 | 43.46378724 | 43.60519678 | 0.00291001 |
| homeostatic | 9dpa | 978.590615 | 978.2537274 | 978.4221712 | -0.001001492 |
| homeostatic | 9dpa | 154.2839178 | 153.3400294 | 153.8119736 | -0.009217974 |
| homeostatic | 9dpa | 247.2897524 | 244.5516258 | 245.9206891 | -0.015976609 |
| homeostatic | 9dpa | 10.11114574 | 9.965239313 | 10.03819252 | -0.022704837 |
| homeostatic | 9dpa | 32.28441145 | 32.0208506 | 32.15263102 | -0.00497959 |
| homeostatic | 9dpa | 340.4126424 | 340.8283795 | 340.620511 | 0.001376026 |
| homeostatic | 9dpa | 56.4231279 | 56.64279567 | 56.53296179 | 0.003738402 |
| homeostatic | 9dpa | 79.24411174 | 79.61150817 | 79.42780996 | -0.002069544 |
| homeostatic | 9dpa | 516.7989353 | 516.5410449 | 516.6699901 | 0.000898996 |
| homeostatic | 9dpa | 94.60598321 | 94.56004006 | 94.58301163 | -0.001575916 |
| homeostatic | 9dpa | 23.60561685 | 23.46899895 | 23.5373079 | -0.012849782 |
| homeostatic | 9dpa | 1385.156577 | 1386.371149 | 1385.763863 | 0.000619718 |
| homeostatic | 9dpa | 111.9775203 | 111.7935975 | 111.8855589 | 0.002311678 |
| homeostatic | 9dpa | 24.85258799 | 24.82786112 | 24.84022456 | -0.003290299 |
| homeostatic | 9dpa | 47.77841281 | 47.94920095 | 47.86380688 | -0.002536791 |
| homeostatic | 9dpa | 82.36645056 | 82.368349 | 82.36739978 | 0.004384163 |
| homeostatic | 9dpa | 66.25119377 | 66.02603556 | 66.13861466 | 0.002737156 |
| homeostatic | 9dpa | 59.84037112 | 59.55488116 | 59.69762614 | -0.008065455 |
| homeostatic | 9dpa | 298.9851794 | 301.1169772 | 300.0510783 | 0.009973355 |
| homeostatic | 9dpa | 10752.90458 | 10742.26114 | 10747.58286 | -0.001304398 |
| homeostatic | 9dpa | 23.86751676 | 23.89788827 | 23.88270252 | 0.004747441 |
| homeostatic | 9dpa | 68.39483984 | 68.57000237 | 68.48242111 | 0.005073492 |
| homeostatic | 9dpa | 18.05663011 | 18.261564 | 18.15909705 | 0.019340292 |
| homeostatic | 9dpa | 2462.605514 | 2464.934987 | 2463.77025 | 0.000539984 |
| homeostatic | 9dpa | 3493.256672 | 3490.21465 | 3491.735661 | -0.000909002 |
| homeostatic | 9dpa | 80.88800216 | 81.43273585 | 81.16036901 | 0.009770432 |
| homeostatic | 9dpa | 83.67305739 | 83.48174703 | 83.57740221 | -0.003920477 |
| homeostatic | 9dpa | 52.82174107 | 53.30598909 | 53.06386508 | 0.011635619 |
| homeostatic | 9dpa | 71.00272924 | 71.91678977 | 71.45975951 | 0.018693044 |
| homeostatic | 9dpa | 61.60399602 | 61.66499229 | 61.63449415 | -0.002636773 |
| homeostatic | 9dpa | 277.2665053 | 276.5878946 | 276.9272 | -0.001043755 |
| homeostatic | 9dpa | 4531.757281 | 4527.565706 | 4529.661493 | -0.000851733 |
| homeostatic | 9dpa | 24.80167619 | 24.61395033 | 24.70781326 | -0.011307836 |
| homeostatic | 9dpa | 26.02627568 | 25.63471073 | 25.8304932 | -0.022006566 |
| homeostatic | 9dpa | 20.98234822 | 20.79785133 | 20.89009977 | -0.014432894 |

| | | | | | |
|---|---|---|---|---|---|
| homeostatic | 9dpa | 58.60581472 | 58.97313823 | 58.78947647 | 0.007968013 |
| homeostatic | 9dpa | 223.0332285 | 223.6189722 | 223.3261003 | 0.002069579 |
| homeostatic | 9dpa | 27.87421414 | 28.05601816 | 27.96511615 | 0.002310561 |
| homeostatic | 9dpa | 24.47189085 | 24.34566718 | 24.40877902 | -0.003798439 |
| homeostatic | 9dpa | 66.60662991 | 66.57688126 | 66.59175559 | 0.004486317 |
| homeostatic | 9dpa | 148.320343 | 148.3701198 | 148.3452314 | -0.002288136 |
| homeostatic | 9dpa | 53.54798906 | 54.01448144 | 53.78123525 | -0.001667645 |
| homeostatic | 9dpa | 14919.1111 | 14906.39053 | 14912.75081 | -0.001093442 |
| homeostatic | 9dpa | 63.51010584 | 63.32236956 | 63.4162377 | -0.005596582 |
| homeostatic | 9dpa | 101.6684097 | 101.9821995 | 101.8253046 | 0.001083138 |
| homeostatic | 9dpa | 58.48233218 | 58.00691639 | 58.24462428 | -0.010529078 |
| homeostatic | 9dpa | 2201.58367 | 2203.062598 | 2202.323134 | -0.000514683 |
| homeostatic | 9dpa | 71.12788531 | 71.4876384 | 71.30776185 | 0.007435799 |
| homeostatic | 9dpa | 55.68302102 | 56.1539832 | 55.91850211 | 0.010435227 |
| homeostatic | 9dpa | 95.82604373 | 95.56130631 | 95.69367502 | -0.002869532 |
| homeostatic | 9dpa | 180.8932926 | 181.8010139 | 181.3471532 | -0.000964728 |
| homeostatic | 9dpa | 431.6910303 | 430.4113749 | 431.0512026 | -0.003823287 |
| homeostatic | 9dpa | 255.041907 | 254.3037599 | 254.6728334 | 0.00076028 |
| homeostatic | 9dpa | 389.2495305 | 389.3430345 | 389.2962825 | 0.001911175 |
| homeostatic | 9dpa | 151.3714675 | 152.2471032 | 151.8092853 | 0.001517942 |
| homeostatic | 9dpa | 48.36156868 | 48.62317872 | 48.4923737 | -0.001330888 |
| homeostatic | 9dpa | 48.6873984 | 49.2350223 | 48.96121035 | 0.016659186 |
| homeostatic | 9dpa | 39.23685643 | 38.71185094 | 38.97435368 | -0.019905982 |
| homeostatic | 9dpa | 167.2198473 | 167.9171487 | 167.568498 | 0.002535026 |
| homeostatic | 9dpa | 38.2940524 | 38.07501913 | 38.18453576 | -0.006688326 |
| homeostatic | 9dpa | 19.22953255 | 19.34159279 | 19.28556267 | 0.009728866 |
| homeostatic | 9dpa | 146.284964 | 145.976847 | 146.1309055 | -0.001603225 |
| homeostatic | 9dpa | 68.15622263 | 68.44834037 | 68.3022815 | 0.003167217 |
| homeostatic | 9dpa | 25.67133725 | 25.38090171 | 25.52611948 | -0.01644095 |
| homeostatic | 9dpa | 20.49856256 | 20.60943212 | 20.55399734 | 0.0047182 |
| homeostatic | 9dpa | 39.85591244 | 39.41986612 | 39.63788928 | -0.01609466 |
| homeostatic | 9dpa | 1654.093057 | 1653.546243 | 1653.81965 | -0.001052305 |
| homeostatic | 9dpa | 651.9014422 | 650.9929002 | 651.4471712 | -0.000651496 |
| homeostatic | 9dpa | 142.9470172 | 144.4171381 | 143.6820776 | 0.014762015 |
| homeostatic | 9dpa | 2133.098078 | 2134.954642 | 2134.02636 | 0.000829249 |
| homeostatic | 9dpa | 18.18997932 | 18.29604928 | 18.2430143 | 0.008747207 |
| homeostatic | 9dpa | 47.84042666 | 47.50389663 | 47.67216165 | -0.008549355 |
| homeostatic | 9dpa | 61.31704987 | 60.83175734 | 61.07440361 | -0.011542533 |
| homeostatic | 9dpa | 34.59563477 | 34.30432321 | 34.44997899 | -0.003353827 |
| homeostatic | 9dpa | 76.12766796 | 76.89560064 | 76.5116343 | 0.014507722 |
| homeostatic | 9dpa | 58.0170291 | 58.23002151 | 58.1235253 | 0.006283026 |
| homeostatic | 9dpa | 27.14417151 | 27.42525853 | 27.28471502 | 0.0141916 |
| homeostatic | 9dpa | 868.8865731 | 868.4086559 | 868.6476145 | 0.000503846 |
| homeostatic | 9dpa | 189.1430817 | 188.4928047 | 188.8179432 | -0.001996716 |
| homeostatic | 9dpa | 554.8164964 | 553.9485106 | 554.3825035 | -0.000783401 |

| | | | | | |
|---|---|---|---|---|---|
| homeostatic | 9dpa | 98.3996327 | 98.72510419 | 98.56236845 | 0.006059367 |
| homeostatic | 9dpa | 26.69678264 | 26.39613778 | 26.54646021 | -0.016773017 |
| homeostatic | 9dpa | 105.0808307 | 105.2848771 | 105.1828539 | 0.002676562 |
| homeostatic | 9dpa | 685.9826907 | 680.2393046 | 683.1109977 | -0.012201835 |
| homeostatic | 9dpa | 86.69545813 | 86.56942407 | 86.6324411 | 0.000838987 |
| homeostatic | 9dpa | 27.02186119 | 26.79228499 | 26.90707309 | -0.010811418 |
| homeostatic | 9dpa | 53.11825622 | 53.03758969 | 53.07792295 | -0.001179244 |
| homeostatic | 9dpa | 116.5715424 | 117.9151173 | 117.2433299 | 0.016408413 |
| homeostatic | 9dpa | 215.943759 | 214.4724651 | 215.2081121 | -0.009926344 |
| homeostatic | 9dpa | 57.64172282 | 57.29995063 | 57.47083672 | -0.005774554 |
| homeostatic | 9dpa | 37.2957126 | 37.28869658 | 37.29220459 | -0.004230043 |
| homeostatic | 9dpa | 332.0111826 | 332.7111328 | 332.3611577 | 0.000998202 |
| homeostatic | 9dpa | 41.80816904 | 41.37086979 | 41.58951941 | -0.015460312 |
| homeostatic | 9dpa | 15.79900747 | 15.69918248 | 15.74909497 | -0.010412554 |
| homeostatic | 9dpa | 88.39014778 | 88.59890703 | 88.49452741 | 0.001767537 |
| homeostatic | 9dpa | 285.3202673 | 284.8485334 | 285.0844004 | -0.00153304 |
| homeostatic | 9dpa | 85.45631714 | 85.4875036 | 85.47191037 | -0.003113889 |
| homeostatic | 9dpa | 21.79286405 | 21.57376645 | 21.68331525 | -0.014914464 |
| homeostatic | 9dpa | 26.97939082 | 27.14068689 | 27.06003885 | 0.005654452 |
| homeostatic | 9dpa | 35.54981467 | 35.86754348 | 35.70867908 | 0.012358596 |
| homeostatic | 9dpa | 56.79138121 | 56.32724824 | 56.55931473 | -0.012436786 |
| homeostatic | 9dpa | 158.8932534 | 158.8996338 | 158.8964436 | -0.001965094 |
| homeostatic | 9dpa | 68.3444384 | 68.71041149 | 68.52742494 | 0.000921448 |
| homeostatic | 9dpa | 124.0051566 | 124.3347722 | 124.1699644 | 0.002908578 |
| homeostatic | 9dpa | 25.03040841 | 25.25603933 | 25.14322387 | 0.01199622 |
| homeostatic | 9dpa | 24.76489267 | 25.08559084 | 24.92524176 | 0.002478339 |
| homeostatic | 9dpa | 29.32120151 | 29.50620094 | 29.41370123 | 0.007164744 |
| homeostatic | 9dpa | 70.28240389 | 69.61625254 | 69.94932821 | -0.001227364 |
| homeostatic | 9dpa | 131.9003306 | 131.2870558 | 131.5936932 | -0.005335321 |
| homeostatic | 9dpa | 395.9591812 | 396.7674874 | 396.3633343 | -0.000299736 |
| homeostatic | 9dpa | 8998.146277 | 9001.660111 | 8999.903194 | 0.000499559 |
| homeostatic | 9dpa | 18.70238725 | 18.85815916 | 18.7802732 | 0.011047416 |
| homeostatic | 9dpa | 16.9393784 | 17.11349965 | 17.02643902 | 0.013143272 |
| homeostatic | 9dpa | 111.9831967 | 112.2937359 | 112.1384663 | 0.001410692 |
| homeostatic | 9dpa | 29.27214767 | 29.20778934 | 29.23996851 | -0.006240256 |
| homeostatic | 9dpa | 24.30085312 | 24.09662779 | 24.19874046 | -0.012473528 |
| homeostatic | 9dpa | 84.94088465 | 85.14948195 | 85.0451833 | 0.004371063 |
| homeostatic | 9dpa | 157.31755 | 157.4295319 | 157.373541 | -0.002392691 |
| homeostatic | 9dpa | 89.16792273 | 88.67908969 | 88.92350621 | -0.008144487 |
| homeostatic | 9dpa | 634.5216177 | 634.8890802 | 634.7053489 | 0.001279787 |
| homeostatic | 9dpa | 14.33441346 | 14.46711397 | 14.40076372 | 0.012108699 |
| homeostatic | 9dpa | 116.5249354 | 117.3288145 | 116.9268749 | 0.009846142 |
| homeostatic | 9dpa | 561.8410289 | 561.8246834 | 561.8328561 | 0.00032579 |
| homeostatic | 9dpa | 26.73191443 | 26.5778406 | 26.65487751 | -0.007610693 |
| homeostatic | 9dpa | 34.37723738 | 34.59508039 | 34.48615889 | 0.007893479 |

| | | | | | |
|---|---|---|---|---|---|
| homeostatic | 9dpa | 35.48282669 | 35.31710563 | 35.39996616 | -0.00769867 |
| homeostatic | 9dpa | 69.14955339 | 69.14019267 | 69.14487303 | 0.002455717 |
| homeostatic | 9dpa | 361.3323619 | 361.457253 | 361.3948074 | -0.001246179 |
| homeostatic | 9dpa | 80.95195768 | 80.92165213 | 80.9368049 | -0.001802655 |
| homeostatic | 9dpa | 446.2562381 | 446.3564313 | 446.3063347 | -0.000362984 |
| homeostatic | 9dpa | 331.0942789 | 330.6022645 | 330.8482717 | -0.000959446 |
| homeostatic | 9dpa | 14.68320131 | 14.7583312 | 14.72076625 | 0.00727314 |
| homeostatic | 9dpa | 480.6062325 | 481.4710723 | 481.0386524 | 0.002341478 |
| homeostatic | 9dpa | 543.9347826 | 543.4751299 | 543.7049563 | -0.000549926 |
| homeostatic | 9dpa | 48.4061239 | 48.03078958 | 48.21845674 | 0.001219586 |
| homeostatic | 9dpa | 20.00700596 | 20.16075199 | 20.08387897 | 0.010386587 |
| homeostatic | 9dpa | 157.7771859 | 157.7683026 | 157.7727443 | 0.001053709 |
| homeostatic | 9dpa | 68.07899054 | 68.42934057 | 68.25416556 | 0.001305391 |
| homeostatic | 9dpa | 104.7064596 | 104.5462554 | 104.6263575 | -0.001899465 |
| homeostatic | 9dpa | 25.7033654 | 25.67918433 | 25.69127487 | -0.001676993 |
| homeostatic | 9dpa | 73.98636033 | 74.31086021 | 74.14861027 | 0.006362095 |
| homeostatic | 9dpa | 41.31316814 | 41.58337935 | 41.44827375 | 0.009635237 |
| homeostatic | 9dpa | 52.57286562 | 52.39192281 | 52.48239421 | -0.003749635 |
| homeostatic | 9dpa | 398.4387086 | 397.8156347 | 398.1271717 | -0.002239835 |
| homeostatic | 9dpa | 89.17796778 | 89.52405532 | 89.35101155 | 0.002202695 |
| homeostatic | 9dpa | 50.35449333 | 50.16543435 | 50.25996384 | -0.001831314 |
| homeostatic | 9dpa | 41.01675221 | 41.29401498 | 41.15538359 | -0.001007155 |
| homeostatic | 9dpa | 113.819442 | 113.6644612 | 113.7419516 | 0.001124746 |
| homeostatic | 9dpa | 24.15912118 | 24.18425963 | 24.17169041 | 0.001602326 |
| homeostatic | 9dpa | 45.90526135 | 45.66469033 | 45.78497584 | -0.007554174 |
| homeostatic | 9dpa | 55.06783675 | 54.9469047 | 55.00737073 | -0.004441972 |
| homeostatic | 9dpa | 77.93024439 | 77.72525375 | 77.82774907 | -0.001799088 |
| homeostatic | 9dpa | 37.86551365 | 37.70195215 | 37.7837329 | -0.00087898 |
| homeostatic | 9dpa | 86.84405832 | 86.99635356 | 86.92020594 | 0.002371525 |
| homeostatic | 9dpa | 25.7719503 | 25.70510819 | 25.73852925 | -0.00418512 |
| homeostatic | 9dpa | 17.25947198 | 17.35164168 | 17.30555683 | 0.004615895 |
| homeostatic | 9dpa | 1547.017407 | 1546.70597 | 1546.861688 | -0.000345701 |
| homeostatic | 9dpa | 37.32486778 | 37.64228478 | 37.48357628 | -0.001215297 |
| homeostatic | 9dpa | 97.95237606 | 98.25200985 | 98.10219296 | 0.003324557 |
| homeostatic | 9dpa | 390.2735797 | 390.1770927 | 390.2253362 | -0.000620708 |
| homeostatic | 9dpa | 25.78123255 | 25.91291794 | 25.84707524 | 0.006806198 |
| homeostatic | 9dpa | 31.87693045 | 31.92926815 | 31.9030993 | 0.003966299 |
| homeostatic | 9dpa | 28.03008772 | 27.91994744 | 27.97501758 | -0.003730876 |
| homeostatic | 9dpa | 686.0667701 | 684.5714755 | 685.3191228 | 0.000291911 |
| homeostatic | 9dpa | 91.76391934 | 91.85328513 | 91.80860224 | -0.001427735 |
| homeostatic | 9dpa | 285.3892552 | 285.6468108 | 285.518033 | 0.000484642 |
| homeostatic | 9dpa | 487.6376657 | 487.9376593 | 487.7876625 | -0.000670873 |
| homeostatic | 9dpa | 113.6764409 | 113.9832702 | 113.8298555 | 0.000798237 |
| homeostatic | 9dpa | 1071.825239 | 1070.966825 | 1071.396032 | -0.000420671 |
| homeostatic | 9dpa | 71.88977641 | 71.91661884 | 71.90319762 | 0.000863113 |

| | | | | | |
|---|---|---|---|---|---|
| homeostatic | 9dpa | 3409.417672 | 3410.062669 | 3409.740171 | 0.000337413 |
| homeostatic | 9dpa | 417.1387876 | 417.5185954 | 417.3286915 | 0.000663976 |
| homeostatic | 9dpa | 49.80823478 | 50.00143266 | 49.90483372 | 0.000519213 |
| homeostatic | 9dpa | 26.34676106 | 26.21774378 | 26.28225242 | -0.006796517 |
| homeostatic | 9dpa | 213.0371655 | 213.4195148 | 213.2283402 | 0.000506761 |
| homeostatic | 9dpa | 25.23578733 | 25.21139532 | 25.22359132 | 0.001284813 |
| homeostatic | 9dpa | 21.9968003 | 21.97125464 | 21.98402747 | -0.002102533 |
| homeostatic | 9dpa | 340.4263043 | 341.2511688 | 340.8387366 | 0.00045219 |
| homeostatic | 9dpa | 38.40131486 | 38.44684822 | 38.42408154 | 0.003316647 |
| homeostatic | 9dpa | 35.25816009 | 35.25666572 | 35.2574129 | -0.002183683 |
| homeostatic | 9dpa | 43.47450959 | 43.32370588 | 43.39910773 | -0.005350187 |
| homeostatic | 9dpa | 48.43242317 | 48.48860885 | 48.46051601 | -0.000537849 |
| homeostatic | 9dpa | 88.84602437 | 88.46289289 | 88.65445863 | -0.006341792 |
| homeostatic | 9dpa | 30.44461087 | 30.47614495 | 30.46037791 | 0.00305744 |
| homeostatic | 9dpa | 165.1205333 | 165.8128244 | 165.4666789 | 0.000413579 |
| homeostatic | 9dpa | 46.5971829 | 46.45949698 | 46.52833994 | -0.005072721 |
| homeostatic | 9dpa | 39.6441412 | 39.63806241 | 39.6411018 | -0.003096072 |
| homeostatic | 9dpa | 32.87593056 | 32.76861849 | 32.82227452 | 0.00138807 |
| homeostatic | 9dpa | 32.03065331 | 32.26065956 | 32.14565643 | -0.000800881 |
| homeostatic | 9dpa | 63.22145882 | 63.32748167 | 63.27447024 | 0.002130326 |
| homeostatic | 9dpa | 61.82001637 | 61.80193609 | 61.81097623 | 0.000836887 |
| homeostatic | 9dpa | 21523.98131 | 21517.70136 | 21520.84133 | -0.000381863 |
| homeostatic | 9dpa | 80.77371402 | 80.03936247 | 80.40653825 | 0.000387788 |
| homeostatic | 9dpa | 1525.335033 | 1524.462781 | 1524.898907 | -0.000297182 |
| homeostatic | 9dpa | 351.1497267 | 351.2480155 | 351.1988711 | 0.000157 |
| homeostatic | 9dpa | 25.28811271 | 25.37534496 | 25.33172883 | 0.00393762 |
| homeostatic | 9dpa | 48.75821785 | 48.4900333 | 48.62412557 | -0.000499724 |
| homeostatic | 9dpa | 17.74939692 | 17.81135192 | 17.78037442 | 0.004472479 |
| homeostatic | 9dpa | 222.3595272 | 222.1628271 | 222.2611771 | -0.000298014 |
| homeostatic | 9dpa | 192.1762891 | 192.1000479 | 192.1381685 | -0.00070208 |
| homeostatic | 9dpa | 5091.749618 | 5090.089335 | 5090.919476 | -0.000491561 |
| homeostatic | 9dpa | 69.35777424 | 69.20252429 | 69.28014926 | -0.003536617 |
| homeostatic | 9dpa | 58.89072953 | 58.74549015 | 58.81810984 | -0.003413641 |
| homeostatic | 9dpa | 452.119193 | 452.6372781 | 452.3782355 | -0.000347214 |
| homeostatic | 9dpa | 96.6393457 | 96.75935282 | 96.69934926 | -0.000624021 |
| homeostatic | 9dpa | 38.83408482 | 38.8691009 | 38.85159286 | 0.000412471 |
| homeostatic | 9dpa | 26.36176694 | 26.71731359 | 26.53954027 | -0.000460795 |
| homeostatic | 9dpa | 60.33790969 | 60.40259292 | 60.37025131 | -0.001337684 |
| homeostatic | 9dpa | 167.3305094 | 167.1894278 | 167.2599686 | -0.000527404 |
| homeostatic | 9dpa | 41.85358608 | 41.67713643 | 41.76536125 | -0.000656354 |
| homeostatic | 9dpa | 139.7100924 | 139.4089402 | 139.5595163 | -0.00021458 |
| homeostatic | 9dpa | 14.5842411 | 14.62338064 | 14.60381087 | 0.002665492 |
| homeostatic | 9dpa | 452.3760024 | 452.432081 | 452.4040417 | 0.000393244 |
| homeostatic | 9dpa | 41.25074444 | 41.13187101 | 41.19130773 | 0.000516734 |
| homeostatic | 9dpa | 123.2600315 | 123.2257592 | 123.2428953 | -0.000862769 |

| | | | | | |
|---|---|---|---|---|---|
| homeostatic | 9dpa | 51.46016157 | 51.51848248 | 51.48932203 | 0.001547572 |
| homeostatic | 9dpa | 70.33772877 | 70.46802928 | 70.40287902 | 0.000788244 |
| homeostatic | 9dpa | 35.00520538 | 34.99402216 | 34.99961377 | -0.001078292 |
| homeostatic | 9dpa | 22.33805671 | 22.32559595 | 22.33182633 | 0.001659364 |
| homeostatic | 9dpa | 51.1473649 | 51.2138737 | 51.1806193 | 0.001297721 |
| homeostatic | 9dpa | 96.40466224 | 97.10494087 | 96.75480155 | -0.000107962 |
| homeostatic | 9dpa | 946.2270657 | 946.4894946 | 946.3582802 | 5.64E-05 |
| homeostatic | 9dpa | 25.02516341 | 25.02378071 | 25.02447206 | 0.00134484 |
| homeostatic | 9dpa | 277.8769948 | 277.8475135 | 277.8622541 | -0.000436068 |
| homeostatic | 9dpa | 32.1769958 | 32.19164088 | 32.18431834 | -0.000540028 |
| homeostatic | 9dpa | 39.19043295 | 39.0930148 | 39.14172388 | -0.000476063 |
| homeostatic | 9dpa | 40.66944058 | 40.67666015 | 40.67305036 | -0.000904946 |
| homeostatic | 9dpa | 60.38240322 | 59.8945942 | 60.13849871 | -9.79E-05 |
| homeostatic | 9dpa | 13.9732631 | 13.97019703 | 13.97173006 | 0.00101318 |
| homeostatic | 9dpa | 70.04127925 | 70.20053338 | 70.12090632 | -0.000163116 |
| homeostatic | 9dpa | 49.28995108 | 49.27928439 | 49.28461773 | 0.000189053 |
| homeostatic | 9dpa | 18.88863309 | 18.86722484 | 18.87792897 | 0.001108226 |
| homeostatic | 9dpa | 186.2081863 | 186.4055069 | 186.3068466 | -0.000257607 |
| homeostatic | 9dpa | 83.58036321 | 83.67325015 | 83.62680668 | 0.000625872 |
| homeostatic | 9dpa | 42.70948635 | 42.74307344 | 42.7262799 | 0.000904248 |
| homeostatic | 9dpa | 30.96675301 | 30.82136356 | 30.89405828 | -0.000153187 |
| homeostatic | 9dpa | 781.7949641 | 780.282272 | 781.038618 | -2.66E-05 |
| homeostatic | 9dpa | 29.14710725 | 29.1473775 | 29.14724237 | 0.000376309 |
| homeostatic | 9dpa | 2751.749098 | 2752.284986 | 2752.017042 | -1.04E-05 |
| homeostatic | 9dpa | 95.45203627 | 94.75152488 | 95.10178058 | -4.65E-05 |
| homeostatic | 9dpa | 15.28768373 | 15.28419508 | 15.28593941 | -0.000349045 |
| homeostatic | 9dpa | 23.04608492 | 23.08139142 | 23.06373817 | 0.000187928 |
| homeostatic | 9dpa | 18.41772707 | 18.42683301 | 18.42228004 | 0.000238939 |
| homeostatic | 9dpa | 197.2601957 | 197.1843851 | 197.2222904 | -1.74E-05 |
| homeostatic | 9dpa | 17.19472827 | 18.64149069 | 17.91810948 | 0.115095708 |
| homeostatic | 9dpa | 12.43265808 | 450.3431204 | 231.3878892 | 5.179141153 |
| homeostatic | 9dpa | 13.31204769 | 30.38791966 | 21.84998368 | 1.192854391 |
| homeostatic | 9dpa | 11.72595709 | 31.18387125 | 21.45491417 | 1.409441425 |
| homeostatic | 9dpa | 78.7288676 | 71.06652479 | 74.89769619 | -0.147839026 |
| homeostatic | 9dpa | 8.79446782 | 12.18856118 | 10.4915145 | 0.472040833 |
| homeostatic | 9dpa | 13.10532625 | 25.36465127 | 19.23498876 | 0.951547455 |
| homeostatic | 9dpa | 21.4186845 | 19.05931935 | 20.23900192 | -0.161526567 |
| homeostatic | 9dpa | 60.32087389 | 27.88342079 | 44.10214734 | -1.109389613 |
| homeostatic | 9dpa | 31.17974954 | 20.36992417 | 25.77483686 | -0.612117561 |
| homeostatic | 9dpa | 18.91853195 | 24.36566564 | 21.64209879 | 0.365257089 |
| homeostatic | 9dpa | 28.63839521 | 30.23890546 | 29.43865033 | 0.077816855 |
| homeostatic | 9dpa | 64.88836779 | 27.0284792 | 45.95842349 | -1.267418516 |
| homeostatic | 9dpa | 11.96318932 | 12.52952653 | 12.24635793 | 0.064596342 |
| homeostatic | 9dpa | 20.52042491 | 39.72776705 | 30.12409598 | 0.951136928 |
| homeostatic | 9dpa | 13.63926755 | 14.41517697 | 14.02722226 | 0.092335961 |

| | | | | | |
|---|---|---|---|---|---|
| homeostatic | 9dpa | 25.20363088 | 12.18283282 | 18.69323185 | -1.049420728 |
| homeostatic | 9dpa | 8.574431124 | 18.62302543 | 13.59872828 | 1.121538847 |
| homeostatic | 9dpa | 11.37070741 | 19.53509121 | 15.45289931 | 0.783740548 |
| homeostatic | 9dpa | 165.9673927 | 87.70668571 | 126.8370392 | -0.92071442 |
| homeostatic | 9dpa | 7.89247112 | 8.268450711 | 8.080460916 | 0.064917614 |
| homeostatic | 9dpa | 15.53072231 | 8.68226276 | 12.10649253 | -0.833529075 |
| homeostatic | 9dpa | 8.117970295 | 8.50469216 | 8.311331228 | 0.064978174 |
| homeostatic | 9dpa | 10.29390709 | 9.390933632 | 9.842420361 | -0.13227305 |
| homeostatic | 9dpa | 8.054768632 | 8.121888547 | 8.088328589 | 0.010997715 |
| homeostatic | 9dpa | 23.85075212 | 24.11185662 | 23.98130437 | 0.015781766 |
| homeostatic | 9dpa | 30.22944164 | 8.68226276 | 19.4558522 | -1.794655272 |
| homeostatic | 9dpa | 15.25338798 | 35.78707141 | 25.5202297 | 1.23069872 |
| homeostatic | 9dpa | 88.23465722 | 28.34897387 | 58.29181554 | -1.637855961 |
| homeostatic | 9dpa | 16.62919976 | 15.35569418 | 15.99244697 | -0.114815114 |
| homeostatic | 9dpa | 24.71011819 | 16.60682143 | 20.65846981 | -0.563238291 |
| homeostatic | 9dpa | 14.88294554 | 24.83297412 | 19.85795983 | 0.737167406 |
| homeostatic | 9dpa | 8.874698462 | 8.268450711 | 8.571574587 | -0.100698024 |
| homeostatic | 9dpa | 23.6446434 | 18.36632507 | 21.00548424 | -0.362178098 |
| homeostatic | 9dpa | 9.459265974 | 9.517095717 | 9.488180846 | 0.014273663 |
| homeostatic | 9dpa | 8.902838564 | 14.88321128 | 11.89302492 | 0.742642517 |
| homeostatic | 9dpa | 8.34346947 | 11.575831 | 9.959650233 | 0.47021843 |
| homeostatic | 9dpa | 47.29396823 | 30.99895227 | 39.14646025 | -0.607787996 |
| homeostatic | 9dpa | 16.01044142 | 16.50230324 | 16.25637233 | 0.040128537 |
| homeostatic | 9dpa | 57.42270541 | 154.3270951 | 105.8749002 | 1.425995363 |
| homeostatic | 9dpa | 24.12793761 | 9.517095717 | 16.82251666 | -1.335708979 |
| homeostatic | 9dpa | 26.15790428 | 27.40400807 | 26.78095618 | 0.066437608 |
| homeostatic | 9dpa | 23.08573917 | 54.73549144 | 38.9106153 | 1.244995141 |
| homeostatic | 9dpa | 101.5940173 | 49.2013115 | 75.39766438 | -1.046839333 |
| homeostatic | 9dpa | 93.75007789 | 33.93159218 | 63.84083504 | -1.463199471 |
| homeostatic | 9dpa | 18.18818723 | 23.04138963 | 20.61478843 | 0.343013039 |
| homeostatic | 9dpa | 183.064618 | 25.5458885 | 104.3052532 | -2.839471685 |
| homeostatic | 9dpa | 10.53870442 | 9.449657956 | 9.99418119 | -0.156189185 |
| homeostatic | 9dpa | 60.45888328 | 33.00460647 | 46.73174487 | -0.874303769 |
| homeostatic | 9dpa | 16.00156204 | 174.327053 | 95.16430753 | 3.447087959 |
| homeostatic | 9dpa | 29.42997565 | 321.3851048 | 175.4075402 | 3.449070062 |
| homeostatic | 9dpa | 43.81882366 | 17.86542529 | 30.84212448 | -1.291803037 |
| homeostatic | 9dpa | 12.20271039 | 30.84452553 | 21.52361796 | 1.339795114 |
| homeostatic | 9dpa | 9.094093617 | 12.09086945 | 10.59248153 | 0.41428738 |
| homeostatic | 9dpa | 71.9732552 | 15.89110682 | 43.93218101 | -2.181588917 |
| homeostatic | 9dpa | 18.58139991 | 10.51889527 | 14.55014759 | -0.816360839 |
| homeostatic | 9dpa | 48.39257757 | 28.34897387 | 38.37077572 | -0.771438095 |
| homeostatic | 9dpa | 39.22813242 | 46.45092762 | 42.83953002 | 0.243278458 |
| homeostatic | 9dpa | 38.71485568 | 50.13028702 | 44.42257135 | 0.373540873 |
| homeostatic | 9dpa | 14.03088729 | 49.08817791 | 31.5595326 | 1.80755404 |
| homeostatic | 9dpa | 36.44599537 | 18.86722484 | 27.65661011 | -0.947375398 |

| | | | | | |
|---|---|---|---|---|---|
| homeostatic | 9dpa | 2965.167346 | 329.1607662 | 1647.164056 | -3.170919961 |
| homeostatic | 9dpa | 12.40245462 | 12.85642755 | 12.62944108 | 0.053519697 |
| homeostatic | 9dpa | 10.59846122 | 8.629506581 | 9.6139839 | -0.299265539 |
| homeostatic | 9dpa | 11.69240608 | 10.39033907 | 11.04137258 | -0.173946757 |
| homeostatic | 9dpa | 8.574431124 | 25.36465127 | 16.9695412 | 1.563167063 |
| homeostatic | 9dpa | 17.4086935 | 12.83512474 | 15.12190912 | -0.442642263 |
| homeostatic | 9dpa | 21.56599343 | 17.03059234 | 19.29829289 | -0.338178923 |
| homeostatic | 9dpa | 16.97103601 | 59.89892803 | 38.43498202 | 1.819883866 |
| homeostatic | 9dpa | 27.28540016 | 12.52079679 | 19.90309848 | -1.124343013 |
| homeostatic | 9dpa | 42.70948635 | 40.35563372 | 41.53256003 | -0.0817685 |
| homeostatic | 9dpa | 15.25338798 | 33.00460647 | 24.12899723 | 1.113024553 |
| homeostatic | 9dpa | 28.65714621 | 57.22481984 | 42.94098302 | 0.994384451 |
| homeostatic | 9dpa | 35.05492685 | 11.575831 | 23.31537892 | -1.597884002 |
| homeostatic | 9dpa | 44.95080559 | 19.03567628 | 31.99324094 | -1.240047071 |
| homeostatic | 9dpa | 25.98312462 | 11.9290238 | 18.95607421 | -1.123749751 |
| homeostatic | 9dpa | 8.624624859 | 14.35912687 | 11.49187587 | 0.739533981 |
| homeostatic | 9dpa | 25.98312462 | 11.9290238 | 18.95607421 | -1.123749751 |
| homeostatic | 9dpa | 24.68396839 | 15.35569418 | 20.01983128 | -0.684660565 |
| homeostatic | 9dpa | 12.85345297 | 13.95949594 | 13.40647445 | 0.116981769 |
| homeostatic | 9dpa | 17.19472827 | 9.8510289 | 13.52287859 | -0.798794744 |
| homeostatic | 9dpa | 18.44801848 | 18.19935848 | 18.32368848 | -0.017296456 |
| homeostatic | 9dpa | 25.98312462 | 11.9290238 | 18.95607421 | -1.123749751 |
| homeostatic | 9dpa | 51.44658675 | 28.1728009 | 39.80969382 | -0.869062032 |
| homeostatic | 9dpa | 12.85345297 | 13.95949594 | 13.40647445 | 0.116981769 |
| homeostatic | 9dpa | 71.50092222 | 96.81116408 | 84.15604315 | 0.437310725 |
| homeostatic | 9dpa | 23.29608346 | 15.73615906 | 19.51612126 | -0.5660784 |
| homeostatic | 9dpa | 11.96318932 | 14.36311578 | 13.16315255 | 0.262008305 |
| homeostatic | 9dpa | 26.43030199 | 20.08052316 | 23.25541257 | -0.39589707 |
| homeostatic | 9dpa | 24.1643059 | 8.121888547 | 16.14309722 | -1.573931666 |
| homeostatic | 9dpa | 422.3953561 | 10.27895464 | 216.3371554 | -5.369437736 |
| homeostatic | 9dpa | 9.696464519 | 35.19997589 | 22.4482202 | 1.85802629 |
| homeostatic | 9dpa | 31.8934476 | 10.91378773 | 21.40361767 | -1.547495503 |
| homeostatic | 9dpa | 27.28540016 | 12.52079679 | 19.90309848 | -1.124343013 |
| homeostatic | 9dpa | 27.28540016 | 12.52079679 | 19.90309848 | -1.124343013 |
| homeostatic | 9dpa | 9.706701443 | 7.614270513 | 8.660485978 | -0.350274555 |
| homeostatic | 9dpa | 573.67666 | 347.6057736 | 460.6412168 | -0.722689145 |
| homeostatic | 9dpa | 12.85345297 | 13.95949594 | 13.40647445 | 0.116981769 |
| homeostatic | 9dpa | 18.44801848 | 18.19935848 | 18.32368848 | -0.017296456 |
| homeostatic | 9dpa | 22.48100402 | 31.86049195 | 27.17074799 | 0.495631165 |
| homeostatic | 9dpa | 51.44658675 | 28.1728009 | 39.80969382 | -0.869062032 |
| homeostatic | 9dpa | 51.44658675 | 28.1728009 | 39.80969382 | -0.869062032 |
| homeostatic | 9dpa | 17.48893975 | 12.32145625 | 14.905198 | -0.508991302 |
| homeostatic | 9dpa | 13.48146519 | 13.54881175 | 13.51513847 | -0.00164587 |
| homeostatic | 9dpa | 1829.1238 | 94.19592675 | 961.6598632 | -4.279070315 |
| homeostatic | 9dpa | 51.96624924 | 59.59165057 | 55.77894991 | 0.196869805 |

| | | | | | |
|---|---|---|---|---|---|
| homeostatic | 9dpa | 11.72595709 | 23.62414489 | 17.67505099 | 1.008936853 |
| homeostatic | 9dpa | 51.44658675 | 42.60599236 | 47.02628955 | -0.272776019 |
| homeostatic | 9dpa | 34.12393998 | 16.90334388 | 25.51364193 | -1.015852271 |
| homeostatic | 9dpa | 12.21206857 | 9.167946242 | 10.69000741 | -0.417724761 |
| homeostatic | 9dpa | 21.6320775 | 20.8123394 | 21.22220845 | -0.055666163 |
| homeostatic | 9dpa | 43.29584157 | 59.39131 | 51.34357579 | 0.455398394 |
| homeostatic | 9dpa | 51.18831269 | 78.90464393 | 65.04647831 | 0.623897244 |
| homeostatic | 9dpa | 9.706701443 | 7.614270513 | 8.660485978 | -0.350274555 |
| homeostatic | 9dpa | 13.63247155 | 49.28816199 | 31.46031677 | 1.856205451 |
| homeostatic | 9dpa | 158.5818119 | 23.65425934 | 91.11803563 | -2.743959539 |
| homeostatic | 9dpa | 48417.39492 | 6802.582625 | 27609.98877 | -2.831369223 |
| homeostatic | 9dpa | 47.99885113 | 29.3096629 | 38.65425702 | -0.716250027 |
| homeostatic | 9dpa | 21.01556438 | 16.19575938 | 18.60566188 | -0.372805696 |
| homeostatic | 9dpa | 26.43030199 | 13.22952114 | 19.82991156 | -0.997861744 |
| homeostatic | 9dpa | 11.04945957 | 12.43664184 | 11.7430507 | 0.168196423 |
| homeostatic | 9dpa | 9.706701443 | 7.614270513 | 8.660485978 | -0.350274555 |
| homeostatic | 9dpa | 36.16778167 | 38.81097242 | 37.48937704 | 0.101053271 |
| homeostatic | 9dpa | 39.75418067 | 52.02688891 | 45.89053479 | 0.38887483 |
| homeostatic | 9dpa | 29.21243904 | 11.68766141 | 20.45005022 | -1.317647271 |
| homeostatic | 9dpa | 18.44801848 | 18.19935848 | 18.32368848 | -0.017296456 |
| homeostatic | 9dpa | 20.58781418 | 21.62029932 | 21.10405675 | 0.071026671 |
| homeostatic | 9dpa | 11.12854821 | 14.72092299 | 12.9247356 | 0.40398876 |
| homeostatic | 9dpa | 10.59846122 | 13.44632115 | 12.02239119 | 0.338690588 |
| homeostatic | 9dpa | 17.74939692 | 13.44632115 | 15.59785904 | -0.402793581 |
| homeostatic | 9dpa | 10.14746287 | 23.86038634 | 17.0039246 | 1.231614081 |
| homeostatic | 9dpa | 8.346411154 | 25.05905306 | 16.70273211 | 1.585801734 |
| homeostatic | 9dpa | 18.44801848 | 18.19935848 | 18.32368848 | -0.017296456 |
| homeostatic | 9dpa | 8.568968645 | 11.61273191 | 10.09085028 | 0.432975461 |
| homeostatic | 9dpa | 21.56599343 | 17.03059234 | 19.29829289 | -0.338178923 |
| homeostatic | 9dpa | 15.85818119 | 12.75703824 | 14.30760972 | -0.313104133 |
| homeostatic | 9dpa | 160.9649306 | 45.50668947 | 103.23581 | -1.823680655 |
| homeostatic | 9dpa | 790.5180858 | 172.9387016 | 481.7283937 | -2.192934109 |
| homeostatic | 9dpa | 217.6928459 | 32.8719697 | 125.2824078 | -2.728359231 |
| homeostatic | 9dpa | 25.20363088 | 10.69593728 | 17.94978408 | -1.240064052 |
| homeostatic | 9dpa | 10.14746287 | 23.86038634 | 17.0039246 | 1.231614081 |
| homeostatic | 9dpa | 15.33394389 | 17.19755893 | 16.26575141 | 0.166614169 |
| homeostatic | 9dpa | 12.47189982 | 11.575831 | 12.02386541 | -0.107386083 |
| homeostatic | 9dpa | 31.06144462 | 17.86542529 | 24.46343496 | -0.795292882 |
| homeostatic | 9dpa | 23.92637864 | 32.23374517 | 28.08006191 | 0.430104314 |
| homeostatic | 9dpa | 18.36210454 | 37.58857959 | 27.97534206 | 1.033093141 |
| homeostatic | 9dpa | 23.90447465 | 23.85804761 | 23.88126113 | -0.003157495 |
| homeostatic | 9dpa | 35.31723491 | 28.80489661 | 32.06106576 | -0.29502871 |
| homeostatic | 9dpa | 14.43194719 | 29.5530867 | 21.99251695 | 1.034075917 |
| homeostatic | 9dpa | 21.35474318 | 18.19935848 | 19.77705083 | -0.227912915 |
| homeostatic | 9dpa | 42.56669688 | 18.27424923 | 30.42047306 | -1.220092897 |

| | | | | | |
|---|---|---|---|---|---|
| homeostatic | 9dpa | 10.65308109 | 18.03029428 | 14.34168768 | 0.757032404 |
| homeostatic | 9dpa | 13.75544967 | 7.614270513 | 10.68486009 | -0.855670647 |
| homeostatic | 9dpa | 9.429367116 | 16.53690142 | 12.98313427 | 0.811612537 |
| homeostatic | 9dpa | 17.24924972 | 13.44632115 | 15.34778544 | -0.361512449 |
| homeostatic | 9dpa | 11.37070741 | 10.1583823 | 10.76454485 | -0.161562573 |
| homeostatic | 9dpa | 15.23407122 | 17.70566756 | 16.46986939 | 0.219198064 |
| homeostatic | 9dpa | 4406.502015 | 650.2627382 | 2528.382376 | -2.760471261 |
| homeostatic | 9dpa | 68.32624998 | 25.51407648 | 46.92016323 | -1.421358385 |
| homeostatic | 9dpa | 13.92383259 | 115.5334217 | 64.72862717 | 3.051797863 |
| homeostatic | 9dpa | 19.22751222 | 17.19755893 | 18.21253557 | -0.158476674 |
| homeostatic | 9dpa | 15.84970602 | 11.91833011 | 13.88401807 | -0.414428687 |
| homeostatic | 9dpa | 9.613756109 | 20.47507994 | 15.04441802 | 1.088813032 |
| homeostatic | 9dpa | 10.91291234 | 23.20835622 | 17.06063428 | 1.090377341 |
| homeostatic | 9dpa | 9.429367116 | 12.69045085 | 11.05990899 | 0.428927309 |
| homeostatic | 9dpa | 22.74141481 | 19.84428171 | 21.29284826 | -0.196063361 |
| homeostatic | 9dpa | 30.4002558 | 12.52079679 | 21.4605263 | -1.279572048 |
| homeostatic | 9dpa | 20.7864997 | 10.4061697 | 15.5963347 | -0.998953642 |
| homeostatic | 9dpa | 16.4146086 | 9.016195943 | 12.71540227 | -0.859115742 |
| homeostatic | 9dpa | 15.07021228 | 10.4061697 | 12.73819099 | -0.535015496 |
| homeostatic | 9dpa | 4632.557697 | 2121.858473 | 3377.208085 | -1.12653658 |
| homeostatic | 9dpa | 9.429367116 | 12.69045085 | 11.05990899 | 0.428927309 |
| homeostatic | 9dpa | 8.568968645 | 37.08990748 | 22.82943806 | 2.111534451 |
| homeostatic | 9dpa | 18.85873423 | 8.50469216 | 13.6817132 | -1.148096619 |
| homeostatic | 9dpa | 13.07895214 | 10.1583823 | 11.61866722 | -0.365865407 |
| homeostatic | 9dpa | 9.181052269 | 16.50230324 | 12.84167775 | 0.84476428 |
| homeostatic | 9dpa | 9.921963694 | 12.83512474 | 11.37854422 | 0.366476038 |
| homeostatic | 9dpa | 13.5112248 | 14.64696983 | 14.07909732 | 0.116576451 |
| homeostatic | 9dpa | 8.79446782 | 23.22546381 | 16.00996582 | 1.397144057 |
| homeostatic | 9dpa | 31.79538366 | 12.35552777 | 22.07545571 | -1.360885822 |
| homeostatic | 9dpa | 10.91291234 | 23.20835622 | 17.06063428 | 1.090377341 |
| homeostatic | 9dpa | 140.9275487 | 73.64916814 | 107.2883584 | -0.936587084 |
| homeostatic | 9dpa | 8.79446782 | 9.449657956 | 9.122062888 | 0.101659604 |
| homeostatic | 9dpa | 70.10985369 | 115.2858271 | 92.69784038 | 0.717652672 |
| homeostatic | 9dpa | 13.58938202 | 27.15756483 | 20.37347342 | 0.999281568 |
| homeostatic | 9dpa | 1966.025959 | 273.882396 | 1119.954178 | -2.843473932 |
| homeostatic | 9dpa | 17.24924972 | 18.19935848 | 17.7243041 | 0.080250512 |
| homeostatic | 9dpa | 12.51961673 | 13.14072295 | 12.83016984 | 0.067820073 |
| homeostatic | 9dpa | 221.959184 | 11.64847712 | 116.8038306 | -4.244349544 |
| homeostatic | 9dpa | 9.470965344 | 30.2542226 | 19.86259397 | 1.672170447 |
| homeostatic | 9dpa | 8.568968645 | 11.91833011 | 10.24364938 | 0.470531552 |
| homeostatic | 9dpa | 25.03040841 | 12.43664184 | 18.73352512 | -1.010499609 |
| homeostatic | 9dpa | 11.72595709 | 13.19806889 | 12.46201299 | 0.168333844 |
| homeostatic | 9dpa | 50.51181517 | 65.38794941 | 57.94988229 | 0.371269757 |
| homeostatic | 9dpa | 8.314599878 | 8.977175058 | 8.645887468 | 0.11084544 |
| homeostatic | 9dpa | 28.41188661 | 13.75191936 | 21.08190299 | -1.052536071 |

| | | | | | |
|---|---|---|---|---|---|
| homeostatic | 9dpa | 23.90291254 | 16.19670503 | 20.04980878 | -0.564639588 |
| homeostatic | 9dpa | 19.47495936 | 10.75227962 | 15.11361949 | -0.859268393 |
| homeostatic | 9dpa | 15.30175378 | 13.95949594 | 14.63062486 | -0.132337177 |
| homeostatic | 9dpa | 140.9275487 | 73.64916814 | 107.2883584 | -0.936587084 |
| homeostatic | 9dpa | 11.06967803 | 18.38171312 | 14.72569558 | 0.728779733 |
| homeostatic | 9dpa | 44.95080559 | 19.03567628 | 31.99324094 | -1.240047071 |
| homeostatic | 9dpa | 25.31744717 | 29.44373772 | 27.38059244 | 0.218550124 |
| homeostatic | 9dpa | 131.5950825 | 50.59087723 | 91.09297988 | -1.378256212 |
| homeostatic | 9dpa | 13.07895214 | 9.016195943 | 11.04757404 | -0.533533176 |
| homeostatic | 9dpa | 17.4086935 | 26.21375487 | 21.81122418 | 0.592083665 |
| homeostatic | 9dpa | 142.3649967 | 23.79415444 | 83.07957557 | -2.582893576 |
| homeostatic | 9dpa | 20.06942656 | 10.39462375 | 15.23202516 | -0.949924713 |
| homeostatic | 9dpa | 13.5112248 | 25.04159358 | 19.27640919 | 0.890216373 |
| homeostatic | 9dpa | 23.38481216 | 11.67521479 | 17.53001347 | -1.002789561 |
| homeostatic | 9dpa | 15.84970602 | 11.91833011 | 13.88401807 | -0.414428687 |
| homeostatic | 9dpa | 40.92423411 | 25.09350139 | 33.00886775 | -0.706282278 |
| homeostatic | 9dpa | 18.08389083 | 16.49758611 | 17.29073847 | -0.132319582 |
| homeostatic | 9dpa | 25.70690593 | 11.61273191 | 18.65981892 | -1.150439253 |
| homeostatic | 9dpa | 16.64005962 | 18.03029428 | 17.33517695 | 0.11425861 |
| homeostatic | 9dpa | 35.62886963 | 43.08934734 | 39.35910848 | 0.272819753 |
| homeostatic | 9dpa | 36.37637447 | 17.72469607 | 27.05053527 | -1.039363542 |
| homeostatic | 9dpa | 1235.639598 | 67.75390975 | 651.6967537 | -4.188587997 |
| homeostatic | 9dpa | 56.39187138 | 12.68946096 | 34.54066617 | -2.143108407 |
| homeostatic | 9dpa | 36.44599537 | 15.11945273 | 25.78272405 | -1.268912595 |
| homeostatic | 9dpa | 16.91243812 | 40.4177742 | 28.66510616 | 1.253853151 |
| homeostatic | 9dpa | 17.13793729 | 180.2522255 | 98.6950814 | 3.393536044 |
| homeostatic | 9dpa | 10.1334186 | 20.30472137 | 15.21906998 | 1.002263348 |
| homeostatic | 9dpa | 38.96156574 | 19.7020578 | 29.33181177 | -0.980562138 |
| homeostatic | 9dpa | 10.65308109 | 29.03182977 | 19.84245543 | 1.445016173 |
| homeostatic | 9dpa | 14.65744637 | 9.47354445 | 12.06549541 | -0.634951953 |
| homeostatic | 9dpa | 8.34346947 | 10.39033907 | 9.366904272 | 0.310550434 |
| homeostatic | 9dpa | 15.33394389 | 10.18496208 | 12.75945299 | -0.58747157 |
| homeostatic | 9dpa | 32.02088471 | 10.35192868 | 21.18640669 | -1.619010408 |
| homeostatic | 9dpa | 8.874698462 | 8.740933609 | 8.807816036 | -0.020544427 |
| homeostatic | 9dpa | 12.47189982 | 15.36092642 | 13.91641312 | 0.30327313 |
| homeostatic | 9dpa | 23.45422947 | 24.23671309 | 23.84547128 | 0.050889231 |
| homeostatic | 9dpa | 12.48004471 | 9.47354445 | 10.97679458 | -0.400801913 |
| homeostatic | 9dpa | 19.48734346 | 22.00307098 | 20.74520722 | 0.173434198 |
| homeostatic | 9dpa | 9.613756109 | 9.213416507 | 9.413586308 | -0.06113521 |
| homeostatic | 9dpa | 77.68954261 | 182.7635596 | 130.2265511 | 1.234111748 |
| homeostatic | 9dpa | 23.90291254 | 16.36272597 | 20.13281925 | -0.545033914 |
| homeostatic | 9dpa | 14.43194719 | 9.8510289 | 12.14148805 | -0.548045169 |
| homeostatic | 9dpa | 73.53224267 | 76.9715987 | 75.25192069 | 0.066456124 |
| homeostatic | 9dpa | 37.28063649 | 13.44632115 | 25.36347882 | -1.473715302 |
| homeostatic | 9dpa | 17.74939692 | 17.00520415 | 17.37730053 | -0.061674019 |

| | | | | | |
|---|---|---|---|---|---|
| homeostatic | 9dpa | 112.4506333 | 69.76302606 | 91.1068297 | -0.688740975 |
| homeostatic | 9dpa | 28.84126833 | 8.740933609 | 18.79110097 | -1.722004069 |
| homeostatic | 9dpa | 21.30616219 | 35.15230139 | 28.22923179 | 0.722216408 |
| homeostatic | 9dpa | 14.18889896 | 26.38072146 | 20.28481021 | 0.89701858 |
| homeostatic | 9dpa | 15.84970602 | 11.91833011 | 13.88401807 | -0.414428687 |
| homeostatic | 9dpa | 19.47495936 | 16.30065997 | 17.88780967 | -0.255813143 |
| homeostatic | 9dpa | 57.07435018 | 42.78374913 | 49.92904965 | -0.417770465 |
| homeostatic | 9dpa | 8.874698462 | 8.268450711 | 8.571574587 | -0.100698024 |
| homeostatic | 9dpa | 16.46143977 | 21.87262349 | 19.16703163 | 0.410732722 |
| homeostatic | 9dpa | 17.19472827 | 9.8510289 | 13.52287859 | -0.798794744 |
| homeostatic | 9dpa | 10.82396039 | 27.80943693 | 19.31669866 | 1.358133281 |
| homeostatic | 9dpa | 12.24140303 | 9.350129126 | 10.79576608 | -0.383393205 |
| homeostatic | 9dpa | 10.57212079 | 18.64149069 | 14.60680574 | 0.817192913 |
| homeostatic | 9dpa | 20.30960047 | 18.42683301 | 19.36821674 | -0.139731818 |
| homeostatic | 9dpa | 12.75737904 | 11.575831 | 12.16660502 | -0.139250557 |
| homeostatic | 9dpa | 21.30616219 | 11.42140577 | 16.36378398 | -0.900213325 |
| homeostatic | 9dpa | 46.22733085 | 19.86388352 | 33.04560719 | -1.220920779 |
| homeostatic | 9dpa | 21.30616219 | 11.42140577 | 16.36378398 | -0.900213325 |
| homeostatic | 9dpa | 23.36995123 | 9.922140854 | 16.64604604 | -1.235244728 |
| homeostatic | 9dpa | 307.9976037 | 83.81973527 | 195.9086695 | -1.875934947 |
| homeostatic | 9dpa | 11.17274359 | 13.69126051 | 12.43200205 | 0.296307781 |
| homeostatic | 9dpa | 14.43194719 | 56.23007028 | 35.33100874 | 1.959992461 |
| homeostatic | 9dpa | 35.07721824 | 17.00520415 | 26.04121119 | -1.045020903 |
| homeostatic | 9dpa | 14.81416206 | 14.53008237 | 14.67212222 | -0.033602968 |
| homeostatic | 9dpa | 28.42172108 | 20.36992417 | 24.39582263 | -0.478260097 |
| homeostatic | 9dpa | 14.46711267 | 19.03419143 | 16.75065205 | 0.398732558 |
| homeostatic | 9dpa | 13.52995049 | 15.6948596 | 14.61240505 | 0.215346143 |
| homeostatic | 9dpa | 15.33004353 | 34.49125154 | 24.91064753 | 1.16988884 |
| homeostatic | 9dpa | 13.58938202 | 14.66871399 | 14.129048 | 0.108419906 |
| homeostatic | 9dpa | 103.8929027 | 55.73429365 | 79.8135982 | -0.896876549 |
| homeostatic | 9dpa | 28.63839521 | 9.8510289 | 19.24471205 | -1.536039322 |
| homeostatic | 9dpa | 10.29390709 | 18.86722484 | 14.58056597 | 0.877295162 |
| homeostatic | 9dpa | 9.094093617 | 10.85282845 | 9.973461033 | 0.258897768 |
| homeostatic | 9dpa | 21.6320775 | 20.8123394 | 21.22220845 | -0.055666163 |
| homeostatic | 9dpa | 19.22751222 | 11.35372822 | 15.29062022 | -0.756322923 |
| homeostatic | 9dpa | 16.97103601 | 14.17448693 | 15.57276147 | -0.259011201 |
| homeostatic | 9dpa | 33.51823076 | 27.91899188 | 30.71861132 | -0.263994292 |
| homeostatic | 9dpa | 21.64792079 | 26.28144589 | 23.96468334 | 0.277446732 |
| homeostatic | 9dpa | 41.86654127 | 154.9955723 | 98.43105681 | 1.887723395 |
| homeostatic | 9dpa | 20.00700596 | 27.87649097 | 23.94174846 | 0.478596723 |
| homeostatic | 9dpa | 21.90941183 | 9.685899405 | 15.79765562 | -1.176894688 |
| homeostatic | 9dpa | 9.094093617 | 9.137124615 | 9.115609116 | 0.005941319 |
| homeostatic | 9dpa | 52.31580857 | 51.01561244 | 51.6657105 | -0.036790424 |
| homeostatic | 9dpa | 56.14929454 | 20.70385735 | 38.42657595 | -1.437690627 |
| homeostatic | 9dpa | 11.37070741 | 8.68226276 | 10.02648508 | -0.383500804 |

| | | | | | |
|---|---|---|---|---|---|
| homeostatic | 9dpa | 15.55944307 | 12.28455534 | 13.9219992 | -0.342036372 |
| homeostatic | 9dpa | 18.03993399 | 36.97738317 | 27.50865858 | 1.033324266 |
| homeostatic | 9dpa | 29.00203658 | 56.3102687 | 42.65615264 | 0.949099403 |
| homeostatic | 9dpa | 27.7334327 | 12.52079679 | 20.12711474 | -1.146753734 |
| homeostatic | 9dpa | 2989.186185 | 556.2711102 | 1772.728648 | -2.425764347 |
| homeostatic | 9dpa | 9.873587355 | 11.91833011 | 10.89595873 | 0.268366382 |
| homeostatic | 9dpa | 9.094093617 | 15.8618262 | 12.47795991 | 0.80516256 |
| homeostatic | 9dpa | 12.48004471 | 49.74656735 | 31.11330603 | 1.995562781 |
| homeostatic | 9dpa | 12.79783044 | 13.19036073 | 12.99409558 | 0.047563859 |
| homeostatic | 9dpa | 41.82231392 | 69.01307459 | 55.41769425 | 0.723375909 |
| homeostatic | 9dpa | 9.094093617 | 14.72092299 | 11.9075083 | 0.694300646 |
| homeostatic | 9dpa | 15.58987477 | 15.98996808 | 15.78992142 | 0.036048964 |
| homeostatic | 9dpa | 100.9371017 | 18.43559993 | 59.6863508 | -2.449334999 |
| homeostatic | 9dpa | 18.18818723 | 10.51889527 | 14.35354125 | -0.78604463 |
| homeostatic | 9dpa | 11.95145627 | 12.28455534 | 12.11800581 | 0.038182175 |
| homeostatic | 9dpa | 16.97103601 | 16.69665915 | 16.83384758 | -0.020428804 |
| homeostatic | 9dpa | 21.6320775 | 63.12157138 | 42.37682444 | 1.545142945 |
| homeostatic | 9dpa | 793.3219845 | 509.2015713 | 651.2617779 | -0.639370706 |
| homeostatic | 9dpa | 10.91291234 | 23.20835622 | 17.06063428 | 1.090377341 |
| homeostatic | 9dpa | 65.45090116 | 9.350129126 | 37.40051514 | -2.802739073 |
| homeostatic | 9dpa | 21.19692244 | 40.95015988 | 31.07354116 | 0.948121981 |
| homeostatic | 9dpa | 21.19692244 | 40.95015988 | 31.07354116 | 0.948121981 |
| homeostatic | 9dpa | 511.9618697 | 252.2598443 | 382.110857 | -1.021632005 |
| homeostatic | 9dpa | 11.41662522 | 13.76909112 | 12.59285817 | 0.277160211 |
| homeostatic | 9dpa | 18.83035269 | 20.95766637 | 19.89400953 | 0.156607621 |
| homeostatic | 9dpa | 8.574431124 | 27.87649097 | 18.22546105 | 1.700959926 |
| homeostatic | 9dpa | 9.470965344 | 10.65997872 | 10.06547203 | 0.167800711 |
| homeostatic | 9dpa | 22.53531012 | 17.7666312 | 20.15097066 | -0.3430031 |
| homeostatic | 9dpa | 16.10953726 | 7.86807953 | 11.9888084 | -1.034812409 |
| homeostatic | 9dpa | 13.35425785 | 13.31133736 | 13.3327976 | -0.004353507 |
| homeostatic | 9dpa | 12.48004471 | 14.69306005 | 13.58655238 | 0.239144584 |
| homeostatic | 9dpa | 3623.288113 | 1664.209596 | 2643.748855 | -1.122552598 |
| homeostatic | 9dpa | 16.36936851 | 18.36632507 | 17.36784679 | 0.168326563 |
| homeostatic | 9dpa | 252.9286065 | 18.28499514 | 135.6068008 | -3.784091455 |
| homeostatic | 9dpa | 10.29390709 | 8.740933609 | 9.517420349 | -0.234665336 |
| homeostatic | 9dpa | 16.01044142 | 16.50230324 | 16.25637233 | 0.040128537 |
| homeostatic | 9dpa | 848.3960815 | 82.15660899 | 465.2763453 | -3.367832354 |
| homeostatic | 9dpa | 8.117970295 | 37.8941778 | 23.00607405 | 2.219314239 |
| homeostatic | 9dpa | 14.03088729 | 12.99327969 | 13.51208349 | -0.110682972 |
| homeostatic | 9dpa | 13.03471337 | 15.52789301 | 14.28130319 | 0.25595025 |
| homeostatic | 9dpa | 13.98094884 | 10.4061697 | 12.19355927 | -0.428185884 |
| homeostatic | 9dpa | 17.74939692 | 12.02159459 | 14.88549576 | -0.558100061 |
| homeostatic | 9dpa | 10.57212079 | 23.15166199 | 16.86189139 | 1.131899051 |
| homeostatic | 9dpa | 27.8913209 | 17.51282218 | 22.70207154 | -0.67195883 |
| homeostatic | 9dpa | 7.666971945 | 14.21330496 | 10.94013845 | 0.887376178 |

| | | | | | |
|---|---|---|---|---|---|
| homeostatic | 9dpa | 14.65744637 | 18.9470889 | 16.80226763 | 0.366989215 |
| homeostatic | 9dpa | 13.5112248 | 26.39613778 | 19.95368129 | 0.965829647 |
| homeostatic | 9dpa | 13.98094884 | 41.34225356 | 27.6616012 | 1.562750272 |
| homeostatic | 9dpa | 14.18889896 | 24.09662779 | 19.14276337 | 0.764867956 |
| homeostatic | 9dpa | 23.95081954 | 17.11349965 | 20.5321596 | -0.489796605 |
| homeostatic | 9dpa | 18.71643151 | 9.685899405 | 14.20116546 | -0.951164291 |
| homeostatic | 9dpa | 52.00616432 | 89.37544023 | 70.69080228 | 0.778428495 |
| homeostatic | 9dpa | 10.65308109 | 11.91833011 | 11.2857056 | 0.158744221 |
| homeostatic | 9dpa | 23.92637864 | 14.66871399 | 19.29754631 | -0.707983326 |
| homeostatic | 9dpa | 9.459265974 | 15.2799104 | 12.36958819 | 0.690453846 |
| homeostatic | 9dpa | 9.470965344 | 9.922140854 | 9.696553099 | 0.065280462 |
| homeostatic | 9dpa | 394.2350535 | 435.4667424 | 414.850898 | 0.143585921 |
| homeostatic | 9dpa | 8.624624859 | 21.31995744 | 14.97229115 | 1.306468055 |
| homeostatic | 9dpa | 14.14405067 | 8.50469216 | 11.32437142 | -0.732890809 |
| homeostatic | 9dpa | 10.1334186 | 12.18856118 | 11.16098989 | 0.269817896 |
| homeostatic | 9dpa | 889.1710016 | 161.6949847 | 525.4329932 | -2.45894325 |
| homeostatic | 9dpa | 17.24924972 | 13.44632115 | 15.34778544 | -0.361512449 |
| homeostatic | 9dpa | 40.55998389 | 23.85804761 | 32.20901575 | -0.766132467 |
| homeostatic | 9dpa | 10.82396039 | 33.43590378 | 22.12993209 | 1.624235259 |
| homeostatic | 9dpa | 14.55054979 | 17.53149211 | 16.04102095 | 0.271249929 |
| homeostatic | 9dpa | 19.22751222 | 18.33589248 | 18.78170235 | -0.070570556 |
| homeostatic | 9dpa | 10.01569338 | 8.268450711 | 9.142072048 | -0.275262781 |
| homeostatic | 9dpa | 36.44599537 | 15.11945273 | 25.78272405 | -1.268912595 |
| homeostatic | 9dpa | 27.00533398 | 70.0301795 | 48.51775674 | 1.372918869 |
| homeostatic | 9dpa | 19.47495936 | 10.18496208 | 14.82996072 | -0.93053195 |
| homeostatic | 9dpa | 34.11212222 | 9.922140854 | 22.01713153 | -1.781020959 |
| homeostatic | 9dpa | 9.24546617 | 12.18856118 | 10.71701368 | 0.400000133 |
| homeostatic | 9dpa | 71.9732552 | 13.95949594 | 42.96637557 | -2.366754325 |
| homeostatic | 9dpa | 10.2613701 | 13.8582271 | 12.0597986 | 0.437489681 |
| homeostatic | 9dpa | 8.834262371 | 10.51889527 | 9.676578819 | 0.25575283 |
| homeostatic | 9dpa | 32.47188118 | 41.5613563 | 37.01661874 | 0.354523884 |
| homeostatic | 9dpa | 187.9252628 | 224.4372643 | 206.1812635 | 0.254365747 |
| homeostatic | 9dpa | 17.58893564 | 11.3071337 | 14.44803467 | -0.641872838 |
| homeostatic | 9dpa | 126.7417874 | 53.55370261 | 90.14774501 | -1.2429108 |
| homeostatic | 9dpa | 10.1334186 | 9.213416507 | 9.673417554 | -0.137082429 |
| homeostatic | 9dpa | 29.88059331 | 19.79710333 | 24.83884832 | -0.594338355 |
| homeostatic | 9dpa | 18.91853195 | 15.36092642 | 17.13972918 | -0.29724975 |
| homeostatic | 9dpa | 57.50228959 | 32.48755419 | 44.99492189 | -0.824358379 |
| homeostatic | 9dpa | 17.13793729 | 17.19755893 | 17.16774811 | 0.006282017 |
| homeostatic | 9dpa | 48.58844304 | 27.64024952 | 38.11434628 | -0.813773468 |
| homeostatic | 9dpa | 65.93664812 | 46.26271859 | 56.09968335 | -0.511494456 |
| homeostatic | 9dpa | 35.88956796 | 10.91378773 | 23.40167785 | -1.717668529 |
| homeostatic | 9dpa | 30.89338696 | 11.67521479 | 21.28430087 | -1.405148123 |
| homeostatic | 9dpa | 25.98312462 | 15.11945273 | 20.55128867 | -0.781024914 |
| homeostatic | 9dpa | 11.27495874 | 12.43664184 | 11.85580029 | 0.139086351 |

| | | | | | |
|---|---|---|---|---|---|
| homeostatic | 9dpa | 8.834262371 | 13.95949594 | 11.39687916 | 0.659471568 |
| homeostatic | 9dpa | 14.74532637 | 15.8618262 | 15.30357628 | 0.108646331 |
| homeostatic | 9dpa | 45.34883394 | 23.22546381 | 34.28714887 | -0.966751377 |
| homeostatic | 9dpa | 11.92537606 | 17.00520415 | 14.4652901 | 0.512285172 |
| homeostatic | 9dpa | 16.01044142 | 10.51889527 | 13.26466834 | -0.603288361 |
| homeostatic | 9dpa | 43.0703424 | 39.4041156 | 41.237229 | -0.127833327 |
| homeostatic | 9dpa | 35.65627583 | 8.849229351 | 22.25275259 | -1.997402557 |
| homeostatic | 9dpa | 9.873587355 | 27.66518286 | 18.76938511 | 1.486089391 |
| homeostatic | 9dpa | 123.9406847 | 87.4352757 | 105.6879802 | -0.50418849 |
| homeostatic | 9dpa | 10.1334186 | 10.65997872 | 10.39669866 | 0.072333147 |
| homeostatic | 9dpa | 11.04945957 | 14.97431219 | 13.01188588 | 0.434203012 |
| homeostatic | 9dpa | 16.4146086 | 17.11349965 | 16.76405413 | 0.058580258 |
| homeostatic | 9dpa | 12.21206857 | 24.36566564 | 18.28886711 | 0.996174858 |
| homeostatic | 9dpa | 30.89338696 | 22.726339 | 26.80986298 | -0.445000464 |
| homeostatic | 9dpa | 37.8370639 | 17.00520415 | 27.42113402 | -1.154006138 |
| homeostatic | 9dpa | 7.441472771 | 8.629506581 | 8.035489676 | 0.210142399 |
| homeostatic | 9dpa | 11.69240608 | 9.183162534 | 10.43778431 | -0.343971409 |
| homeostatic | 9dpa | 9.737479679 | 8.883315598 | 9.310397639 | -0.132262258 |
| homeostatic | 9dpa | 10.91291234 | 47.97891867 | 29.4459155 | 2.135513183 |
| homeostatic | 9dpa | 10.29390709 | 17.00938432 | 13.65164571 | 0.725658636 |
| homeostatic | 9dpa | 9.470965344 | 42.13229684 | 25.80163109 | 2.150992088 |
| homeostatic | 9dpa | 15.33004353 | 17.72469607 | 16.5273698 | 0.207254783 |
| homeostatic | 9dpa | 19.47495936 | 41.6246788 | 30.54981908 | 1.096126584 |
| homeostatic | 9dpa | 11.95145627 | 13.14072295 | 12.54608961 | 0.13234036 |
| homeostatic | 9dpa | 18.94193069 | 16.69665915 | 17.81929492 | -0.180509781 |
| homeostatic | 9dpa | 7.666971945 | 39.92480486 | 23.7958884 | 2.377993236 |
| homeostatic | 9dpa | 12.21206857 | 22.44293764 | 17.32750311 | 0.878022661 |
| homeostatic | 9dpa | 57.03380955 | 15.36092642 | 36.19736799 | -1.889625079 |
| homeostatic | 9dpa | 23.92637864 | 9.922140854 | 16.92425975 | -1.269201959 |
| homeostatic | 9dpa | 27.05990098 | 7.614270513 | 17.33708575 | -1.831135977 |
| homeostatic | 9dpa | 18.71643151 | 12.99327969 | 15.8548556 | -0.527426349 |
| homeostatic | 9dpa | 66.60573282 | 41.39661394 | 54.00117338 | -0.688570589 |
| homeostatic | 9dpa | 25.46346213 | 13.70200404 | 19.58273308 | -0.893879175 |
| homeostatic | 9dpa | 120.515026 | 173.6473048 | 147.0811654 | 0.526960305 |
| homeostatic | 9dpa | 43.81882366 | 42.47815092 | 43.14848729 | -0.045512779 |
| homeostatic | 9dpa | 14.88294554 | 15.59193563 | 15.23744058 | 0.065942928 |
| homeostatic | 9dpa | 21.30616219 | 12.68946096 | 16.99781157 | -0.744342988 |
| homeostatic | 9dpa | 13.30445132 | 14.97473201 | 14.13959166 | 0.168599685 |
| homeostatic | 9dpa | 29.62076207 | 8.849229351 | 19.23499571 | -1.738252163 |
| homeostatic | 9dpa | 63.07258158 | 54.31512966 | 58.69385562 | -0.215894615 |
| homeostatic | 9dpa | 27.0224496 | 16.36272597 | 21.69258779 | -0.721237511 |
| homeostatic | 9dpa | 11.68497562 | 10.65997872 | 11.17247717 | -0.132295743 |
| homeostatic | 9dpa | 23.90291254 | 16.86362574 | 20.38326914 | -0.501587773 |
| homeostatic | 9dpa | 14.74532637 | 13.70568692 | 14.22550665 | -0.105354901 |
| homeostatic | 9dpa | 31.15993497 | 25.75031793 | 28.45512645 | -0.274777542 |

| | | | | | |
|---|---|---|---|---|---|
| homeostatic | 9dpa | 9.921963694 | 31.18387125 | 20.55291747 | 1.650141144 |
| homeostatic | 9dpa | 14.46711267 | 16.24377709 | 15.35544488 | 0.167333822 |
| homeostatic | 9dpa | 13.35425785 | 22.44293764 | 17.89859775 | 0.749782543 |
| homeostatic | 9dpa | 25.25590759 | 8.68226276 | 16.96908517 | -1.536439114 |
| homeostatic | 9dpa | 16.36936851 | 38.32516158 | 27.34726505 | 1.227041668 |
| homeostatic | 9dpa | 101.0178897 | 46.71775852 | 73.8678241 | -1.10206418 |
| homeostatic | 9dpa | 44.64883662 | 34.01040829 | 39.32962246 | -0.393340971 |
| homeostatic | 9dpa | 36.98186468 | 38.74359762 | 37.86273115 | 0.066574622 |
| homeostatic | 9dpa | 18.26543316 | 12.35552777 | 15.31048047 | -0.561654992 |
| homeostatic | 9dpa | 9.696464519 | 10.1583823 | 9.927423411 | 0.065323679 |
| homeostatic | 9dpa | 9.613756109 | 11.35372822 | 10.48374217 | 0.243655459 |
| homeostatic | 9dpa | 26.15790428 | 9.685899405 | 17.92190184 | -1.433799455 |
| homeostatic | 9dpa | 15.58987477 | 14.19216028 | 14.89101753 | -0.132577341 |
| homeostatic | 9dpa | 41.94284653 | 11.575831 | 26.75933876 | -1.857570807 |
| homeostatic | 9dpa | 17.19472827 | 16.06441852 | 16.6295734 | -0.097386568 |
| homeostatic | 9dpa | 20.29492574 | 8.862348034 | 14.57863689 | -1.200540308 |
| homeostatic | 9dpa | 12.47189982 | 13.44632115 | 12.95911049 | 0.105719179 |
| homeostatic | 9dpa | 28.18739686 | 10.65997872 | 19.42368779 | -1.404267695 |
| homeostatic | 9dpa | 14.65744637 | 17.41909786 | 16.03827211 | 0.245512589 |
| homeostatic | 9dpa | 15.33394389 | 20.16948173 | 17.75171281 | 0.392263398 |
| homeostatic | 9dpa | 36.37637447 | 16.30065997 | 26.33851722 | -1.157934587 |
| homeostatic | 9dpa | 9.459265974 | 8.375697564 | 8.917481769 | -0.17535015 |
| homeostatic | 9dpa | 9.152032789 | 8.268450711 | 8.71024175 | -0.145124737 |
| homeostatic | 9dpa | 16.1363949 | 16.19670503 | 16.16654996 | 0.003696298 |
| homeostatic | 9dpa | 37.6755307 | 22.03959008 | 29.85756039 | -0.771635047 |
| homeostatic | 9dpa | 11.37070741 | 54.06132064 | 32.71601402 | 2.249943441 |
| homeostatic | 9dpa | 21.56599343 | 15.2799104 | 18.42295192 | -0.499589453 |
| homeostatic | 9dpa | 42.61232438 | 10.1583823 | 26.38535334 | -2.068358893 |
| homeostatic | 9dpa | 28.36797174 | 11.1033481 | 19.73565992 | -1.352893847 |
| homeostatic | 9dpa | 10.91291234 | 11.91833011 | 11.41562123 | 0.123979735 |
| homeostatic | 9dpa | 25.25590759 | 52.56289179 | 38.90939969 | 1.055878163 |
| homeostatic | 9dpa | 19.74717471 | 9.449657956 | 14.59841633 | -1.063068823 |
| homeostatic | 9dpa | 15.33394389 | 53.98296388 | 34.65845389 | 1.813258869 |
| homeostatic | 9dpa | 20.24540587 | 8.740933609 | 14.49316974 | -1.210973497 |
| homeostatic | 9dpa | 9.613756109 | 21.39187456 | 15.50281534 | 1.152086806 |
| homeostatic | 9dpa | 9.613756109 | 9.390933632 | 9.502344871 | -0.034677076 |
| homeostatic | 9dpa | 33.41439792 | 25.64371976 | 29.52905884 | -0.38013856 |
| homeostatic | 9dpa | 7.794937386 | 12.02159459 | 9.908265988 | 0.628467012 |
| homeostatic | 9dpa | 12.51961673 | 10.6308652 | 11.57524097 | -0.234891072 |
| homeostatic | 9dpa | 81.92366163 | 28.80887614 | 55.36626888 | -1.502211373 |
| homeostatic | 9dpa | 11.92537606 | 13.14072295 | 12.5330495 | 0.137973486 |
| homeostatic | 9dpa | 16.01044142 | 16.77314287 | 16.39179214 | 0.066026473 |
| homeostatic | 9dpa | 33.83478789 | 75.7883556 | 54.81157174 | 1.163221249 |
| homeostatic | 9dpa | 11.37070741 | 9.922140854 | 10.64642413 | -0.195503759 |
| homeostatic | 9dpa | 8.054768632 | 10.91378773 | 9.484278183 | 0.43749392 |

| | | | | | |
|---|---|---|---|---|---|
| homeostatic | 9dpa | 16.64005962 | 54.39648103 | 35.51827033 | 1.708716663 |
| homeostatic | 9dpa | 7.666971945 | 10.51889527 | 9.092933606 | 0.457652883 |
| homeostatic | 9dpa | 14.46711267 | 21.20475712 | 17.8359349 | 0.5542921 |
| homeostatic | 9dpa | 16.01044142 | 8.50469216 | 12.25756679 | -0.913642925 |
| homeostatic | 9dpa | 10.57212079 | 24.87328367 | 17.72270223 | 1.234965723 |
| homeostatic | 9dpa | 17.52746342 | 15.35569418 | 16.4415788 | -0.190110335 |
| homeostatic | 9dpa | 49.40014468 | 18.03239189 | 33.71626828 | -1.447921347 |
| homeostatic | 9dpa | 15.25338798 | 8.68226276 | 11.96782537 | -0.807522182 |
| homeostatic | 9dpa | 283.799904 | 5.583798376 | 144.6918512 | -5.672959545 |
| homeostatic | 9dpa | 78.57543766 | 8.862348034 | 43.71889285 | -3.159923886 |
| homeostatic | 9dpa | 10.59846122 | 21.2617304 | 15.93009581 | 1.002619636 |
| homeostatic | 9dpa | 47.80582507 | 16.36272597 | 32.08427552 | -1.544637874 |
| homeostatic | 9dpa | 31.11888613 | 71.5305561 | 51.32472111 | 1.199981527 |
| homeostatic | 9dpa | 23.09173753 | 12.68592629 | 17.88883191 | -0.861083186 |
| homeostatic | 9dpa | 48.84827428 | 9.517095717 | 29.182685 | -2.355176534 |
| homeostatic | 9dpa | 9.613756109 | 9.137124615 | 9.375440362 | -0.07422742 |
| homeostatic | 9dpa | 12.51961673 | 10.6308652 | 11.57524097 | -0.234891072 |
| homeostatic | 9dpa | 9.98403577 | 27.40400807 | 18.69402192 | 1.457724088 |
| homeostatic | 9dpa | 10.29390709 | 9.390933632 | 9.842420361 | -0.13227305 |
| homeostatic | 9dpa | 30.66008705 | 13.93824548 | 22.29916627 | -1.13714948 |
| homeostatic | 9dpa | 31.8934476 | 31.72612714 | 31.80978737 | -0.007535441 |
| homeostatic | 9dpa | 10.29390709 | 11.61273191 | 10.9533195 | 0.171687874 |
| homeostatic | 9dpa | 31.69941204 | 14.64696983 | 23.17319093 | -1.113699344 |
| homeostatic | 9dpa | 11.95223732 | 12.18283282 | 12.06753507 | 0.026910324 |
| homeostatic | 9dpa | 38.71485568 | 23.62414489 | 31.16950029 | -0.712541203 |
| homeostatic | 9dpa | 9.921963694 | 11.42140577 | 10.67168473 | 0.200362559 |
| homeostatic | 9dpa | 29.12010433 | 29.94946402 | 29.53478417 | 0.040575968 |
| homeostatic | 9dpa | 28.18739686 | 13.8582271 | 21.02281198 | -1.021983408 |
| homeostatic | 9dpa | 9.470965344 | 13.02339414 | 11.24717974 | 0.460642253 |
| homeostatic | 9dpa | 24.68396839 | 43.23218515 | 33.95807677 | 0.80853739 |
| homeostatic | 9dpa | 9.470965344 | 19.84428171 | 14.65762353 | 1.065140116 |
| homeostatic | 9dpa | 30.66008705 | 17.41909786 | 24.03959246 | -0.817855245 |
| homeostatic | 9dpa | 17.19472827 | 16.49758611 | 16.84615719 | -0.059649826 |
| homeostatic | 9dpa | 9.24546617 | 11.575831 | 10.41064858 | 0.322349557 |
| homeostatic | 9dpa | 12.62795379 | 20.27784833 | 16.45290106 | 0.681551868 |
| homeostatic | 9dpa | 19.16742986 | 10.65997872 | 14.91370429 | -0.84821098 |
| homeostatic | 9dpa | 41.71734735 | 9.517095717 | 25.61722153 | -2.128118144 |
| homeostatic | 9dpa | 13.91068526 | 52.64698356 | 33.27883441 | 1.92188211 |
| homeostatic | 9dpa | 42.84491059 | 15.52789301 | 29.1864018 | -1.461298178 |
| homeostatic | 9dpa | 13.98094884 | 36.06058855 | 25.0207687 | 1.364460381 |
| homeostatic | 9dpa | 36.98186468 | 85.45782612 | 61.2198454 | 1.207089783 |
| homeostatic | 9dpa | 25.03923346 | 34.26421731 | 29.65172538 | 0.452670457 |
| homeostatic | 9dpa | 10.1334186 | 23.83666023 | 16.98503942 | 1.232436327 |
| homeostatic | 9dpa | 110.0930141 | 103.9609268 | 107.0269705 | -0.081761577 |
| homeostatic | 9dpa | 40.01401191 | 11.91833011 | 25.96617101 | -1.750466189 |

| | | | | | |
|---|---|---|---|---|---|
| homeostatic | 9dpa | 13.5112248 | 8.50469216 | 11.00795848 | -0.66756433 |
| homeostatic | 9dpa | 7.666971945 | 11.68766141 | 9.677316676 | 0.609258245 |
| homeostatic | 9dpa | 26.15790428 | 29.695655 | 27.92677964 | 0.181893974 |
| homeostatic | 9dpa | 35.61135426 | 12.22392832 | 23.91764129 | -1.545386635 |
| homeostatic | 9dpa | 10.65308109 | 9.685899405 | 10.16949025 | -0.137094321 |
| homeostatic | 9dpa | 17.66852474 | 19.03419143 | 18.35135809 | 0.109571502 |
| homeostatic | 9dpa | 36.44599537 | 35.44939213 | 35.94769375 | -0.040797191 |
| homeostatic | 9dpa | 37.67526796 | 42.07835995 | 39.87681396 | 0.157020143 |
| homeostatic | 9dpa | 39.22813242 | 10.51889527 | 24.87351384 | -1.894642143 |
| homeostatic | 9dpa | 8.054768632 | 27.50383873 | 17.77930368 | 1.77028906 |
| homeostatic | 9dpa | 19.48734346 | 8.977175058 | 14.23225926 | -1.117946385 |
| homeostatic | 9dpa | 56.19916844 | 11.18676163 | 33.69296503 | -2.324806543 |
| homeostatic | 9dpa | 31.34438531 | 20.70385735 | 26.02412133 | -0.596919434 |
| homeostatic | 9dpa | 21.64792079 | 14.35912687 | 18.00352383 | -0.59025895 |
| homeostatic | 9dpa | 13.07604414 | 13.44632115 | 13.26118265 | 0.038280722 |
| homeostatic | 9dpa | 15.57996749 | 26.14232876 | 20.86114812 | 0.747034458 |
| homeostatic | 9dpa | 20.06942656 | 17.48186722 | 18.77564689 | -0.199994016 |
| homeostatic | 9dpa | 19.19674565 | 25.87919026 | 22.53796795 | 0.432491396 |
| homeostatic | 9dpa | 15.02354008 | 12.35552777 | 13.68953393 | -0.277989783 |
| homeostatic | 9dpa | 10.8503345 | 9.779142658 | 10.31473858 | -0.152832553 |
| homeostatic | 9dpa | 33.27991459 | 27.21555442 | 30.2477345 | -0.288072053 |
| homeostatic | 9dpa | 40.52217556 | 45.98982575 | 43.25600066 | 0.17781626 |
| homeostatic | 9dpa | 103.2068576 | 25.36465127 | 64.28575444 | -2.027960761 |
| homeostatic | 9dpa | 10.1334186 | 10.15236068 | 10.14288964 | 0.001909448 |
| homeostatic | 9dpa | 8.574431124 | 12.04831389 | 10.31137251 | 0.490875776 |
| homeostatic | 9dpa | 119.5377694 | 47.01204833 | 83.27490889 | -1.346254405 |
| homeostatic | 9dpa | 32.17078193 | 17.41909786 | 24.79493989 | -0.886930435 |
| homeostatic | 9dpa | 65.47747404 | 9.8510289 | 37.66425147 | -2.728405112 |
| homeostatic | 9dpa | 37.6755307 | 17.48186722 | 27.57869896 | -1.107560703 |
| homeostatic | 9dpa | 75.8218129 | 30.47514691 | 53.14847991 | -1.314789966 |
| homeostatic | 9dpa | 14.679227 | 20.05091235 | 17.36506967 | 0.449563564 |
| homeostatic | 9dpa | 12.21206857 | 45.12211674 | 28.66709265 | 1.885513553 |
| homeostatic | 9dpa | 22.09891914 | 14.05751757 | 18.07821835 | -0.656202177 |
| homeostatic | 9dpa | 24.68396839 | 24.80535213 | 24.74466026 | 0.007145377 |
| homeostatic | 9dpa | 15.25338798 | 16.50230324 | 15.87784561 | 0.11189727 |
| homeostatic | 9dpa | 7.666971945 | 12.04831389 | 9.85764292 | 0.64970823 |
| homeostatic | 9dpa | 32.17078193 | 9.183162534 | 20.67697223 | -1.803809691 |
| homeostatic | 9dpa | 47.80582507 | 21.20475712 | 34.5052911 | -1.171233665 |
| homeostatic | 9dpa | 31.70211394 | 57.35972639 | 44.53092017 | 0.850259259 |
| homeostatic | 9dpa | 34.81738699 | 25.97584768 | 30.39661734 | -0.424061497 |
| homeostatic | 9dpa | 64.26726484 | 26.93152517 | 45.59939501 | -1.254985361 |
| homeostatic | 9dpa | 49.52203951 | 29.695655 | 39.60884726 | -0.737884349 |
| homeostatic | 9dpa | 8.874698462 | 23.62414489 | 16.24942168 | 1.413660172 |
| homeostatic | 9dpa | 12.62795379 | 8.68226276 | 10.65510828 | -0.537231275 |
| homeostatic | 9dpa | 32.47188118 | 88.67804396 | 60.57496257 | 1.447755802 |

| | | | | | |
|---|---|---|---|---|---|
| homeostatic | 9dpa | 11.95145627 | 13.70568692 | 12.8285716 | 0.195353028 |
| homeostatic | 9dpa | 36.44599537 | 15.11945273 | 25.78272405 | -1.268912595 |
| homeostatic | 9dpa | 23.45191419 | 33.31020468 | 28.38105943 | 0.504253424 |
| homeostatic | 9dpa | 11.95145627 | 51.02815296 | 31.48980461 | 2.092462326 |
| homeostatic | 9dpa | 20.52042491 | 15.22854103 | 17.87448297 | -0.431767515 |
| homeostatic | 9dpa | 13.77105605 | 18.27424923 | 16.02265264 | 0.407725599 |
| homeostatic | 9dpa | 27.54315681 | 11.9290238 | 19.73609031 | -1.207483831 |
| homeostatic | 9dpa | 8.568968645 | 8.740933609 | 8.654951127 | 0.026623021 |
| homeostatic | 9dpa | 24.57941006 | 63.87002548 | 44.22471777 | 1.376245621 |
| homeostatic | 9dpa | 14.18889896 | 11.33958955 | 12.76424425 | -0.322463753 |
| homeostatic | 9dpa | 8.79446782 | 11.01979504 | 9.907131431 | 0.326974893 |
| homeostatic | 9dpa | 26.83440181 | 18.36632507 | 22.60036344 | -0.545480488 |
| homeostatic | 9dpa | 16.23594059 | 10.68586186 | 13.46090122 | -0.600790838 |
| homeostatic | 9dpa | 12.48004471 | 27.80943693 | 20.14474082 | 1.155355368 |
| homeostatic | 9dpa | 22.34548717 | 13.35732732 | 17.85140725 | -0.739219536 |
| homeostatic | 9dpa | 8.902838564 | 23.60423859 | 16.25353858 | 1.407502292 |
| homeostatic | 9dpa | 14.29071854 | 16.50230324 | 15.39651089 | 0.205288811 |
| homeostatic | 9dpa | 11.95223732 | 10.01799549 | 10.98511641 | -0.250526769 |
| homeostatic | 9dpa | 42.84484322 | 14.88321128 | 28.86402725 | -1.525725594 |
| homeostatic | 9dpa | 98.86273342 | 28.34897387 | 63.60585365 | -1.801810889 |
| homeostatic | 9dpa | 49.6857108 | 11.81207244 | 30.74889162 | -2.071941718 |
| homeostatic | 9dpa | 17.80567713 | 8.121888547 | 12.96378284 | -1.13280654 |
| homeostatic | 9dpa | 46.18347505 | 13.45187791 | 29.81767648 | -1.779909743 |
| homeostatic | 9dpa | 11.72595709 | 12.28455534 | 12.00525622 | 0.065630401 |
| homeostatic | 9dpa | 12.51961673 | 13.14072295 | 12.83016984 | 0.067820073 |
| homeostatic | 9dpa | 74.31173641 | 35.73085059 | 55.0212935 | -1.05525303 |
| homeostatic | 9dpa | 23.6446434 | 13.69126051 | 18.66795195 | -0.785200934 |
| homeostatic | 9dpa | 8.597364135 | 10.18496208 | 9.39116311 | 0.249715089 |
| homeostatic | 9dpa | 31.96258118 | 31.4201127 | 31.69134694 | -0.024727249 |
| homeostatic | 9dpa | 7.794937386 | 14.64696983 | 11.22095361 | 0.910106437 |
| homeostatic | 9dpa | 20.58781418 | 27.91899188 | 24.25340303 | 0.439654856 |
| homeostatic | 9dpa | 7.89247112 | 47.84014331 | 27.86630721 | 2.591348434 |
| homeostatic | 9dpa | 17.58893564 | 34.01876864 | 25.80385214 | 0.950568761 |
| homeostatic | 9dpa | 13.52995049 | 69.98198965 | 41.75597007 | 2.368753313 |
| homeostatic | 9dpa | 49.92017885 | 15.73615906 | 32.82816896 | -1.665884782 |
| homeostatic | 9dpa | 16.1363949 | 13.22952114 | 14.68295802 | -0.285746561 |
| homeostatic | 9dpa | 27.28540016 | 18.19935848 | 22.74237932 | -0.582666774 |
| homeostatic | 9dpa | 9.921963694 | 11.42140577 | 10.67168473 | 0.200362559 |
| homeostatic | 9dpa | 13.07895214 | 17.36452552 | 15.22173883 | 0.409801736 |
| homeostatic | 9dpa | 12.20271039 | 21.37172372 | 16.78721705 | 0.811251172 |
| homeostatic | 9dpa | 15.78494224 | 30.2542226 | 23.01958242 | 0.93605591 |
| homeostatic | 9dpa | 50.96281352 | 11.9290238 | 31.44591866 | -2.096000974 |
| homeostatic | 9dpa | 83.05246847 | 153.053693 | 118.0530807 | 0.885632965 |
| homeostatic | 9dpa | 21.42245529 | 12.56518944 | 16.99382237 | -0.768476444 |
| homeostatic | 9dpa | 13.25139356 | 14.36311578 | 13.80725467 | 0.113590133 |

| | | | | | |
|---|---|---|---|---|---|
| homeostatic | 9dpa | 9.429367116 | 23.85804761 | 16.64370736 | 1.339926087 |
| homeostatic | 9dpa | 63.23223407 | 34.80199427 | 49.01711417 | -0.86416711 |
| homeostatic | 9dpa | 27.17876404 | 33.22635172 | 30.20255788 | 0.291458536 |
| homeostatic | 9dpa | 54.42519445 | 32.92722637 | 43.67621041 | -0.723633488 |
| homeostatic | 9dpa | 56.12354918 | 22.87232543 | 39.4979373 | -1.295911262 |
| homeostatic | 9dpa | 10.01569338 | 21.53869031 | 15.77719185 | 1.107624793 |
| homeostatic | 9dpa | 30.4002558 | 24.87328367 | 27.63676974 | -0.289834462 |
| homeostatic | 9dpa | 9.459265974 | 20.7892475 | 15.12425674 | 1.137207636 |
| homeostatic | 9dpa | 13.98094884 | 9.016195943 | 11.49857239 | -0.62965052 |
| homeostatic | 9dpa | 19.41340289 | 11.81207244 | 15.61273767 | -0.71608593 |
| homeostatic | 9dpa | 10.2613701 | 18.19059156 | 14.22598083 | 0.827029971 |
| homeostatic | 9dpa | 28.65601163 | 12.94425987 | 20.80013575 | -1.146757104 |
| homeostatic | 9dpa | 59.71552545 | 17.03059234 | 38.37305889 | -1.8061173 |
| homeostatic | 9dpa | 26.15208828 | 10.68586186 | 18.41897507 | -1.286897903 |
| homeostatic | 9dpa | 12.62795379 | 40.16104631 | 26.39450005 | 1.667620288 |
| homeostatic | 9dpa | 11.27495874 | 47.48453123 | 29.37974499 | 2.07257944 |
| homeostatic | 9dpa | 43.12312429 | 11.81207244 | 27.46759837 | -1.868075424 |
| homeostatic | 9dpa | 8.34346947 | 8.740933609 | 8.54220154 | 0.065035159 |
| homeostatic | 9dpa | 8.34346947 | 25.82317976 | 17.08332462 | 1.626959793 |
| homeostatic | 9dpa | 18.91853195 | 10.18496208 | 14.55174702 | -0.888696695 |
| homeostatic | 9dpa | 31.99457609 | 53.154326 | 42.57445105 | 0.732697688 |
| homeostatic | 9dpa | 12.62795379 | 13.22952114 | 12.92873747 | 0.065735397 |
| homeostatic | 9dpa | 14.88294554 | 16.49758611 | 15.69026583 | 0.146776379 |
| homeostatic | 9dpa | 37.28063649 | 38.73624924 | 38.00844286 | 0.056603067 |
| homeostatic | 9dpa | 36.37637447 | 53.98296388 | 45.17966918 | 0.569040816 |
| homeostatic | 9dpa | 16.91243812 | 9.213416507 | 13.06292731 | -0.877193799 |
| homeostatic | 9dpa | 22.81352382 | 27.04858783 | 24.93105582 | 0.247654463 |
| homeostatic | 9dpa | 29.3545334 | 9.137124615 | 19.24582901 | -1.684667156 |
| homeostatic | 9dpa | 22.53531012 | 22.3351935 | 22.43525181 | -0.012784391 |
| homeostatic | 9dpa | 20.52666845 | 9.449657956 | 14.9881632 | -1.118921357 |
| homeostatic | 9dpa | 8.874698462 | 8.629506581 | 8.752102522 | -0.040212004 |
| homeostatic | 9dpa | 16.91243812 | 17.19755893 | 17.05499852 | 0.025374992 |
| homeostatic | 9dpa | 16.36936851 | 8.849229351 | 12.60929893 | -0.882656503 |
| homeostatic | 9dpa | 78.76753113 | 43.58796834 | 61.17774974 | -0.853798693 |
| homeostatic | 9dpa | 38.59000955 | 11.81207244 | 25.201041 | -1.708225562 |
| homeostatic | 9dpa | 13.25139356 | 14.97431219 | 14.11285288 | 0.173815702 |
| homeostatic | 9dpa | 67.42425329 | 30.71089107 | 49.06757218 | -1.135077026 |
| homeostatic | 9dpa | 20.29492574 | 70.58416642 | 45.43954608 | 1.795659632 |
| homeostatic | 9dpa | 22.08565593 | 30.47514691 | 26.28040142 | 0.464566749 |
| homeostatic | 9dpa | 9.696464519 | 12.22392832 | 10.96019642 | 0.329065032 |
| homeostatic | 9dpa | 11.96318932 | 21.57376645 | 16.76847789 | 0.851153024 |
| homeostatic | 9dpa | 37.93536194 | 12.18856118 | 25.06196156 | -1.634553424 |
| homeostatic | 9dpa | 18.36210454 | 9.8510289 | 14.10656672 | -0.893567424 |
| homeostatic | 9dpa | 20.52042491 | 31.38971921 | 25.95507206 | 0.613540458 |
| homeostatic | 9dpa | 56.47738214 | 131.0614917 | 93.76943691 | 1.214613062 |

| | | | | | |
|---|---|---|---|---|---|
| homeostatic | 9dpa | 25.44714711 | 15.52789301 | 20.48752006 | -0.70865024 |
| homeostatic | 9dpa | 33.51823076 | 15.11945273 | 24.31884174 | -1.14839031 |
| homeostatic | 9dpa | 37.43286303 | 10.65997872 | 24.04642087 | -1.813344792 |
| homeostatic | 9dpa | 13.58938202 | 12.04831389 | 12.81884796 | -0.172737816 |
| homeostatic | 9dpa | 25.46346213 | 29.05769821 | 27.26058017 | 0.19054033 |
| homeostatic | 9dpa | 21.97888271 | 34.2269993 | 28.102941 | 0.638362425 |
| homeostatic | 9dpa | 12.40245462 | 28.93422795 | 20.66834128 | 1.220261272 |
| homeostatic | 9dpa | 31.69941204 | 9.183162534 | 20.44128729 | -1.782776857 |
| homeostatic | 9dpa | 18.64031824 | 19.20115803 | 18.92073813 | 0.045516548 |
| homeostatic | 9dpa | 13.07604414 | 11.33958955 | 12.20781684 | -0.204566715 |
| homeostatic | 9dpa | 18.64031824 | 35.44939213 | 27.04485519 | 0.92679746 |
| homeostatic | 9dpa | 12.17695544 | 8.849229351 | 10.5130924 | -0.457432425 |
| homeostatic | 9dpa | 14.421385 | 22.20655667 | 18.31397084 | 0.625330874 |
| homeostatic | 9dpa | 7.794937386 | 8.740933609 | 8.267935497 | 0.165485892 |
| homeostatic | 9dpa | 10.39324985 | 28.87245588 | 19.63285286 | 1.473962426 |
| homeostatic | 9dpa | 19.47495936 | 20.16948173 | 19.82222055 | 0.049217856 |
| homeostatic | 9dpa | 9.706701443 | 11.01979504 | 10.36324824 | 0.18784826 |
| homeostatic | 9dpa | 16.889031 | 30.23890546 | 23.56396823 | 0.840355653 |
| homeostatic | 9dpa | 9.459265974 | 16.77314287 | 13.11620442 | 0.827492909 |
| homeostatic | 9dpa | 14.88294554 | 17.25901316 | 16.07097935 | 0.211890701 |
| homeostatic | 9dpa | 20.58781418 | 22.37352327 | 21.48066872 | 0.122381377 |
| homeostatic | 9dpa | 11.68497562 | 10.91378773 | 11.29938168 | -0.098332392 |
| homeostatic | 9dpa | 14.65744637 | 15.11945273 | 14.88844955 | 0.043559824 |
| homeostatic | 9dpa | 21.14424159 | 46.45092762 | 33.79758461 | 1.135084744 |
| homeostatic | 9dpa | 11.95145627 | 25.04159358 | 18.49652493 | 1.065544539 |
| homeostatic | 9dpa | 28.84126833 | 17.19755893 | 23.01941363 | -0.743497202 |
| homeostatic | 9dpa | 72.31750076 | 75.11968341 | 73.71859209 | 0.054484645 |
| homeostatic | 9dpa | 11.40676191 | 9.167946242 | 10.28735408 | -0.318387122 |
| homeostatic | 9dpa | 12.21206857 | 11.33958955 | 11.77582906 | -0.10675529 |
| homeostatic | 9dpa | 10.29390709 | 12.75703824 | 11.52547266 | 0.310674843 |
| homeostatic | 9dpa | 13.07895214 | 13.70200404 | 13.39047809 | 0.065782551 |
| homeostatic | 9dpa | 20.06942656 | 27.80943693 | 23.93943175 | 0.468211216 |
| homeostatic | 9dpa | 17.79104631 | 42.49867502 | 30.14486066 | 1.256790117 |
| homeostatic | 9dpa | 13.52995049 | 27.64024952 | 20.58510001 | 1.029201615 |
| homeostatic | 9dpa | 19.39292904 | 19.7020578 | 19.54749342 | 0.02390502 |
| homeostatic | 9dpa | 26.90142971 | 29.76642256 | 28.33392614 | 0.14642324 |
| homeostatic | 9dpa | 12.85345297 | 9.779142658 | 11.31629781 | -0.399739917 |
| homeostatic | 9dpa | 17.81443481 | 9.898551667 | 13.85649324 | -0.849648331 |
| homeostatic | 9dpa | 33.98613058 | 16.19575938 | 25.09094498 | -1.063503908 |
| homeostatic | 9dpa | 56.14929454 | 15.2799104 | 35.71460247 | -1.880437195 |
| homeostatic | 9dpa | 17.52746342 | 15.59193563 | 16.55969953 | -0.168086782 |
| homeostatic | 9dpa | 8.346411154 | 24.36566564 | 16.3560384 | 1.546500325 |
| homeostatic | 9dpa | 39.93696093 | 22.54048986 | 31.23872539 | -0.822186902 |
| homeostatic | 9dpa | 12.17695544 | 68.75959681 | 40.46827613 | 2.495166716 |
| homeostatic | 9dpa | 10.65308109 | 10.4061697 | 10.5296254 | -0.034597131 |

| | | | | | |
|---|---|---|---|---|---|
| homeostatic | 9dpa | 35.17787128 | 24.44785664 | 29.81286396 | -0.527075248 |
| homeostatic | 9dpa | 18.02673125 | 31.18740592 | 24.60706859 | 0.791533917 |
| homeostatic | 9dpa | 24.96008943 | 36.04088043 | 30.50048493 | 0.530169178 |
| homeostatic | 9dpa | 13.86671635 | 33.92140109 | 23.89405872 | 1.29013152 |
| homeostatic | 9dpa | 22.32441831 | 36.56568355 | 29.44505093 | 0.712091026 |
| homeostatic | 9dpa | 33.51009801 | 18.3207821 | 25.91544005 | -0.871017211 |
| homeostatic | 9dpa | 30.14042456 | 36.3231116 | 33.23176808 | 0.268310951 |
| homeostatic | 9dpa | 13.98094884 | 14.64696983 | 14.31395934 | 0.06586775 |
| homeostatic | 9dpa | 47.28928681 | 28.58521532 | 37.93725106 | -0.726192013 |
| homeostatic | 9dpa | 44.71033958 | 17.51282218 | 31.11158088 | -1.35326423 |
| homeostatic | 9dpa | 15.02354008 | 15.58550861 | 15.30452434 | 0.051251176 |
| homeostatic | 9dpa | 15.57996749 | 33.5602849 | 24.57012619 | 1.10894701 |
| homeostatic | 9dpa | 24.12841171 | 13.14072295 | 18.63456733 | -0.880362135 |
| homeostatic | 9dpa | 9.181052269 | 10.01799549 | 9.599523881 | 0.131156365 |
| homeostatic | 9dpa | 11.43257483 | 12.22392832 | 11.82825158 | 0.093470119 |
| homeostatic | 9dpa | 13.52995049 | 35.14379393 | 24.33687221 | 1.374539981 |
| homeostatic | 9dpa | 11.64804173 | 10.39462375 | 11.02133274 | -0.163186973 |
| homeostatic | 9dpa | 17.66852474 | 16.30065997 | 16.98459236 | -0.116095327 |
| homeostatic | 9dpa | 36.37637447 | 20.55300605 | 28.46469026 | -0.823551375 |
| homeostatic | 9dpa | 17.52746342 | 15.11945273 | 16.32345808 | -0.212475314 |
| homeostatic | 9dpa | 12.51961673 | 10.6308652 | 11.57524097 | -0.234891072 |
| homeostatic | 9dpa | 29.31489273 | 13.35732732 | 21.33611003 | -1.131536699 |
| homeostatic | 9dpa | 25.93240511 | 10.15236068 | 18.0423829 | -1.3544597 |
| homeostatic | 9dpa | 12.48004471 | 10.86710665 | 11.67357568 | -0.198657982 |
| homeostatic | 9dpa | 24.42413714 | 21.2617304 | 22.84293377 | -0.199956454 |
| homeostatic | 9dpa | 48.81084154 | 56.98212256 | 52.89648205 | 0.222862288 |
| homeostatic | 9dpa | 12.99156231 | 12.18283282 | 12.58719757 | -0.093381894 |
| homeostatic | 9dpa | 62.04165624 | 23.09662056 | 42.5691384 | -1.425748632 |
| homeostatic | 9dpa | 14.14405067 | 21.82757547 | 17.98581307 | 0.626237234 |
| homeostatic | 9dpa | 18.36210454 | 28.11503514 | 23.23856984 | 0.613810916 |
| homeostatic | 9dpa | 9.470965344 | 10.65997872 | 10.06547203 | 0.167800711 |
| homeostatic | 9dpa | 16.64005962 | 18.03029428 | 17.33517695 | 0.11425861 |
| homeostatic | 9dpa | 39.17086122 | 14.69306005 | 26.93196064 | -1.407180286 |
| homeostatic | 9dpa | 18.18818723 | 16.30065997 | 17.2444236 | -0.157929691 |
| homeostatic | 9dpa | 27.73639851 | 14.64696983 | 21.19168417 | -0.921738135 |
| homeostatic | 9dpa | 23.6446434 | 68.74626163 | 46.19545252 | 1.539929362 |
| homeostatic | 9dpa | 10.53870442 | 12.18283282 | 11.36076862 | 0.209438673 |
| homeostatic | 9dpa | 13.52995049 | 17.41909786 | 15.47452418 | 0.360876558 |
| homeostatic | 9dpa | 11.72595709 | 12.28455534 | 12.00525622 | 0.065630401 |
| homeostatic | 9dpa | 53.5255251 | 10.18496208 | 31.85524359 | -2.389465754 |
| homeostatic | 9dpa | 57.9423679 | 44.61733838 | 51.27985314 | -0.377881524 |
| homeostatic | 9dpa | 10.37296204 | 13.14072295 | 11.7568425 | 0.336446182 |
| homeostatic | 9dpa | 76.23854442 | 77.36420273 | 76.80137358 | 0.021907628 |
| homeostatic | 9dpa | 11.72595709 | 12.28455534 | 12.00525622 | 0.065630401 |
| homeostatic | 9dpa | 10.29390709 | 21.02548895 | 15.65969802 | 1.031434685 |

| | | | | | |
|---|---|---|---|---|---|
| homeostatic | 9dpa | 20.2668372 | 11.91833011 | 16.09258366 | -0.76908697 |
| homeostatic | 9dpa | 20.52666845 | 32.69900826 | 26.61283836 | 0.670538931 |
| homeostatic | 9dpa | 15.58987477 | 28.59090644 | 22.09039061 | 0.874993351 |
| homeostatic | 9dpa | 11.50045792 | 9.517095717 | 10.50877682 | -0.270426419 |
| homeostatic | 9dpa | 9.470965344 | 19.53509121 | 14.50302828 | 1.044521685 |
| homeostatic | 9dpa | 13.91068526 | 12.43664184 | 13.17366355 | -0.161481714 |
| homeostatic | 9dpa | 29.88059331 | 9.898551667 | 19.88957249 | -1.594733325 |
| homeostatic | 9dpa | 26.9867294 | 27.80943693 | 27.39808317 | 0.042364751 |
| homeostatic | 9dpa | 65.17356683 | 9.183162534 | 37.17836468 | -2.822897302 |
| homeostatic | 9dpa | 8.574431124 | 14.88321128 | 11.7288212 | 0.795687331 |
| homeostatic | 9dpa | 26.13859753 | 8.883315598 | 17.51095656 | -1.558435194 |
| homeostatic | 9dpa | 14.81038103 | 13.70200404 | 14.25619253 | -0.112073466 |
| homeostatic | 9dpa | 45.36247697 | 16.86362574 | 31.11305136 | -1.421042291 |
| homeostatic | 9dpa | 33.85159151 | 34.03032335 | 33.94095743 | 0.010626477 |
| homeostatic | 9dpa | 38.1152776 | 63.61427137 | 50.86477449 | 0.739882883 |
| homeostatic | 9dpa | 51.74790521 | 17.00520415 | 34.37655468 | -1.607068457 |
| homeostatic | 9dpa | 20.00700596 | 9.898551667 | 14.95277881 | -1.015998985 |
| homeostatic | 9dpa | 53.52523672 | 13.95949594 | 33.74236633 | -1.939525176 |
| homeostatic | 9dpa | 14.43194719 | 8.515296168 | 11.47362168 | -0.757600464 |
| homeostatic | 9dpa | 14.88294554 | 37.58857959 | 26.23576257 | 1.334261943 |
| homeostatic | 9dpa | 7.666971945 | 15.36092642 | 11.51394918 | 1.002676732 |
| homeostatic | 9dpa | 20.29492574 | 9.685899405 | 14.99041257 | -1.067894431 |
| homeostatic | 9dpa | 23.00091584 | 8.032209262 | 15.51656255 | -1.51838455 |
| homeostatic | 9dpa | 15.53072231 | 26.88162124 | 21.20617177 | 0.793669078 |
| homeostatic | 9dpa | 12.24140303 | 12.52952653 | 12.38546478 | 0.031410583 |
| homeostatic | 9dpa | 10.1334186 | 11.61273191 | 10.87307525 | 0.193336271 |
| homeostatic | 9dpa | 45.99013058 | 55.51674049 | 50.75343553 | 0.271593361 |
| homeostatic | 9dpa | 9.873587355 | 9.213416507 | 9.543501931 | -0.09960841 |
| homeostatic | 9dpa | 11.43257483 | 11.42140577 | 11.4269903 | -0.002110718 |
| homeostatic | 9dpa | 31.06144462 | 13.70200404 | 22.38172433 | -1.180246864 |
| homeostatic | 9dpa | 11.64804173 | 11.67521479 | 11.66162826 | 0.003536277 |
| homeostatic | 9dpa | 33.10743091 | 35.43621733 | 34.27182412 | 0.098424596 |
| homeostatic | 9dpa | 36.03422515 | 67.96328527 | 51.99875521 | 0.910983402 |
| homeostatic | 9dpa | 20.97142326 | 32.8375614 | 26.90449233 | 0.64601494 |
| homeostatic | 9dpa | 15.07021228 | 10.18496208 | 12.62758718 | -0.561160516 |
| homeostatic | 9dpa | 15.33004353 | 8.862348034 | 12.09619578 | -0.794819756 |
| homeostatic | 9dpa | 13.03471337 | 11.81207244 | 12.42339291 | -0.141151482 |
| homeostatic | 9dpa | 56.94770377 | 17.56508341 | 37.25639359 | -1.687795107 |
| homeostatic | 9dpa | 14.43194719 | 9.8510289 | 12.14148805 | -0.548045169 |
| homeostatic | 9dpa | 13.86671635 | 13.19806889 | 13.53239262 | -0.071184617 |
| homeostatic | 9dpa | 11.96318932 | 9.449657956 | 10.70642364 | -0.339159733 |
| homeostatic | 9dpa | 18.85873423 | 47.7682999 | 33.31351707 | 1.342097821 |
| homeostatic | 9dpa | 18.44801848 | 9.137124615 | 13.79257155 | -1.014500736 |
| homeostatic | 9dpa | 34.03789325 | 13.69126051 | 23.86457688 | -1.310821033 |
| homeostatic | 9dpa | 9.094093617 | 11.33958955 | 10.21684158 | 0.318540468 |

| | | | | | |
|---|---|---|---|---|---|
| homeostatic | 9dpa | 13.75544967 | 14.41072838 | 14.08308902 | 0.0658475 |
| homeostatic | 9dpa | 20.58781418 | 10.39033907 | 15.48907663 | -0.989636598 |
| homeostatic | 9dpa | 59.64034849 | 11.9290238 | 35.78468614 | -2.32365507 |
| homeostatic | 9dpa | 55.64274103 | 14.36311578 | 35.0029284 | -1.956236046 |
| homeostatic | 9dpa | 16.91739394 | 10.4061697 | 13.66178182 | -0.701226063 |
| homeostatic | 9dpa | 11.12854821 | 21.31995744 | 16.22425282 | 0.93847688 |
| homeostatic | 9dpa | 8.85331892 | 18.16017419 | 13.50674656 | 1.043648847 |
| homeostatic | 9dpa | 11.92537606 | 21.49797185 | 16.71167395 | 0.85107155 |
| homeostatic | 9dpa | 25.59566087 | 23.85804761 | 24.72685424 | -0.101251214 |
| homeostatic | 9dpa | 70.68336305 | 68.69638359 | 69.68987332 | -0.039515471 |
| homeostatic | 9dpa | 44.4311431 | 10.39462375 | 27.41288343 | -2.095499683 |
| homeostatic | 9dpa | 13.75544967 | 13.8582271 | 13.80683838 | 0.012315669 |
| homeostatic | 9dpa | 20.7864997 | 19.13555736 | 19.96102853 | -0.119291441 |
| homeostatic | 9dpa | 9.094093617 | 15.82817708 | 12.46113535 | 0.799598626 |
| homeostatic | 9dpa | 32.47188118 | 36.29468944 | 34.38328531 | 0.159712734 |
| homeostatic | 9dpa | 17.4086935 | 30.55488625 | 23.98178987 | 0.812934403 |
| homeostatic | 9dpa | 18.36210454 | 15.11945273 | 16.74077863 | -0.279615549 |
| homeostatic | 9dpa | 54.30473045 | 20.16948173 | 37.23710609 | -1.430767408 |
| homeostatic | 9dpa | 8.314599878 | 9.167946242 | 8.74127306 | 0.136850631 |
| homeostatic | 9dpa | 8.834262371 | 9.644742649 | 9.23950251 | 0.125805253 |
| homeostatic | 9dpa | 78.98869884 | 35.14379393 | 57.06624638 | -1.169458237 |
| homeostatic | 9dpa | 8.834262371 | 10.08474087 | 9.459501618 | 0.187257855 |
| homeostatic | 9dpa | 26.50278711 | 35.61105033 | 31.05691872 | 0.425344729 |
| homeostatic | 9dpa | 12.73173106 | 10.86710665 | 11.79941886 | -0.2282657 |
| homeostatic | 9dpa | 8.79446782 | 11.3071337 | 10.05080076 | 0.356999675 |
| homeostatic | 9dpa | 17.52746342 | 15.73615906 | 16.63181124 | -0.155445415 |
| homeostatic | 9dpa | 12.47189982 | 17.24562577 | 14.85876279 | 0.467652156 |
| homeostatic | 9dpa | 184.115113 | 356.6233583 | 270.3692357 | 0.954769407 |
| homeostatic | 9dpa | 9.094093617 | 10.39033907 | 9.742216345 | 0.188614658 |
| homeostatic | 9dpa | 52.02596286 | 49.08817791 | 50.55707038 | -0.082809528 |
| homeostatic | 9dpa | 10.14746287 | 11.42140577 | 10.78443432 | 0.167986047 |
| homeostatic | 9dpa | 14.81038103 | 17.36452552 | 16.08745328 | 0.231931502 |
| homeostatic | 9dpa | 13.63247155 | 11.575831 | 12.60415127 | -0.234976852 |
| homeostatic | 9dpa | 11.50045792 | 10.1583823 | 10.82942011 | -0.180518226 |
| homeostatic | 9dpa | 9.470965344 | 19.03419143 | 14.25257839 | 1.007105969 |
| homeostatic | 9dpa | 15.80805664 | 13.8582271 | 14.83314187 | -0.186273314 |
| homeostatic | 9dpa | 9.470965344 | 10.65997872 | 10.06547203 | 0.167800711 |
| homeostatic | 9dpa | 25.25590759 | 20.47507994 | 22.86549376 | -0.305472965 |
| homeostatic | 9dpa | 18.58139991 | 16.77314287 | 17.67727139 | -0.147046171 |
| homeostatic | 9dpa | 27.51089933 | 50.55567006 | 39.0332847 | 0.87715518 |
| homeostatic | 9dpa | 38.12261327 | 26.04678828 | 32.08470078 | -0.545977653 |
| homeostatic | 9dpa | 8.902838564 | 9.167946242 | 9.035392403 | 0.039412807 |
| homeostatic | 9dpa | 16.1363949 | 24.75345485 | 20.44492488 | 0.616361399 |
| homeostatic | 9dpa | 9.094093617 | 21.39187456 | 15.24298409 | 1.232252026 |
| homeostatic | 9dpa | 13.52995049 | 17.11349965 | 15.32172507 | 0.335303745 |

| | | | | | |
|---|---|---|---|---|---|
| homeostatic | 9dpa | 9.470965344 | 10.65997872 | 10.06547203 | 0.167800711 |
| homeostatic | 9dpa | 103.4045756 | 183.9498654 | 143.6772205 | 0.830779052 |
| homeostatic | 9dpa | 10.2613701 | 22.03959008 | 16.15048009 | 1.105712211 |
| homeostatic | 9dpa | 8.314599878 | 10.18496208 | 9.249780981 | 0.296800159 |
| homeostatic | 9dpa | 27.96189768 | 9.684062309 | 18.82298 | -1.526157118 |
| homeostatic | 9dpa | 47.85275728 | 38.70315289 | 43.27795508 | -0.305016684 |
| homeostatic | 9dpa | 28.06177459 | 33.31020468 | 30.68598963 | 0.2462025 |
| homeostatic | 9dpa | 25.51475808 | 24.36566564 | 24.94021186 | -0.066431264 |
| homeostatic | 9dpa | 15.84970602 | 52.56289179 | 34.2062989 | 1.728813112 |
| homeostatic | 9dpa | 54.80809991 | 47.96990423 | 51.38900207 | -0.192255712 |
| homeostatic | 9dpa | 28.84126833 | 14.46711397 | 21.65419115 | -0.995899298 |
| homeostatic | 9dpa | 57.96287433 | 23.38790344 | 40.67538889 | -1.309099222 |
| homeostatic | 9dpa | 31.43958079 | 10.15236068 | 20.79597074 | -1.631520382 |
| homeostatic | 9dpa | 13.25139356 | 14.66871399 | 13.96005377 | 0.144017159 |
| homeostatic | 9dpa | 66.00922391 | 36.06058855 | 51.03490623 | -0.874501381 |
| homeostatic | 9dpa | 24.40542077 | 23.85804761 | 24.13173419 | -0.032663984 |
| homeostatic | 9dpa | 76.39038638 | 9.183162534 | 42.78677446 | -3.051745417 |
| homeostatic | 9dpa | 35.5441293 | 33.20195342 | 34.37304136 | -0.098884459 |
| homeostatic | 9dpa | 57.76952234 | 29.18803697 | 43.47877965 | -0.985386009 |
| homeostatic | 9dpa | 79.43283535 | 55.66033932 | 67.54658733 | -0.511577094 |
| homeostatic | 9dpa | 10.1334186 | 10.4061697 | 10.26979415 | 0.037551051 |
| homeostatic | 9dpa | 15.33394389 | 66.92600756 | 41.12997573 | 2.123929126 |
| homeostatic | 9dpa | 12.21206857 | 11.9290238 | 12.07054619 | -0.034502881 |
| homeostatic | 9dpa | 9.706701443 | 10.15236068 | 9.929531063 | 0.065005751 |
| homeostatic | 9dpa | 44.4311431 | 14.97473201 | 29.70293755 | -1.569539735 |
| homeostatic | 9dpa | 47.35482672 | 25.67024948 | 36.5125381 | -0.885307574 |
| homeostatic | 9dpa | 28.5820609 | 18.70025825 | 23.64115958 | -0.608852569 |
| homeostatic | 9dpa | 29.61248708 | 11.68766141 | 20.65007424 | -1.332722161 |
| homeostatic | 9dpa | 18.02673125 | 10.18496208 | 14.10584667 | -0.819036158 |
| homeostatic | 9dpa | 9.181052269 | 8.849229351 | 9.01514081 | -0.047264836 |
| homeostatic | 9dpa | 16.62919976 | 17.51282218 | 17.07101097 | 0.074224423 |
| homeostatic | 9dpa | 62.16488501 | 69.46540635 | 65.81514568 | 0.159986331 |
| homeostatic | 9dpa | 68.71878517 | 73.95799164 | 71.3383884 | 0.106254285 |
| homeostatic | 9dpa | 26.9867294 | 22.67917909 | 24.83295425 | -0.250432699 |
| homeostatic | 9dpa | 27.96189768 | 12.68946096 | 20.32567932 | -1.137233607 |
| homeostatic | 9dpa | 20.52042491 | 8.977175058 | 14.74879999 | -1.193428302 |
| homeostatic | 9dpa | 109.3379861 | 23.14937673 | 66.24368142 | -2.239175015 |
| homeostatic | 9dpa | 16.889031 | 18.64149069 | 17.76526085 | 0.140391156 |
| homeostatic | 9dpa | 13.77105605 | 9.517095717 | 11.64407588 | -0.528662404 |
| homeostatic | 9dpa | 13.75544967 | 33.72725149 | 23.74135058 | 1.293684766 |
| homeostatic | 9dpa | 10.53870442 | 22.9198656 | 16.72928501 | 1.120164646 |
| homeostatic | 9dpa | 23.00091584 | 8.032209262 | 15.51656255 | -1.51838455 |
| homeostatic | 9dpa | 16.91739394 | 39.42216884 | 28.16978139 | 1.220092584 |
| homeostatic | 9dpa | 24.46225773 | 7.614270513 | 16.03826412 | -1.684835039 |
| homeostatic | 9dpa | 11.09337308 | 30.2542226 | 20.67379784 | 1.447044607 |

| | | | | | |
|---|---|---|---|---|---|
| homeostatic | 9dpa | 10.39324985 | 9.685899405 | 10.03957463 | -0.101471138 |
| homeostatic | 9dpa | 27.28228085 | 12.52079679 | 19.90153882 | -1.123455551 |
| homeostatic | 9dpa | 9.873587355 | 23.87622259 | 16.87490497 | 1.275641477 |
| homeostatic | 9dpa | 19.75317306 | 8.883315598 | 14.31824433 | -1.15324818 |
| homeostatic | 9dpa | 9.613756109 | 8.977175058 | 9.295465584 | -0.098602533 |
| homeostatic | 9dpa | 9.706701443 | 17.48186722 | 13.59428433 | 0.849925818 |
| homeostatic | 9dpa | 10.59846122 | 11.9290238 | 11.26374251 | 0.16809556 |
| homeostatic | 9dpa | 9.152032789 | 25.27783503 | 17.21493391 | 1.466837452 |
| homeostatic | 9dpa | 18.03993399 | 43.70466805 | 30.87230102 | 1.27551134 |
| homeostatic | 9dpa | 49.88759927 | 21.97045475 | 35.92902701 | -1.183017912 |
| homeostatic | 9dpa | 12.48004471 | 14.66871399 | 13.57437935 | 0.231339578 |
| homeostatic | 9dpa | 18.02673125 | 10.08474087 | 14.05573606 | -0.841118662 |
| homeostatic | 9dpa | 26.15790428 | 41.10601211 | 33.6319582 | 0.651365086 |
| homeostatic | 9dpa | 59.52046145 | 41.29350885 | 50.40698515 | -0.531254263 |
| homeostatic | 9dpa | 47.80582507 | 12.52079679 | 30.16331093 | -1.933108637 |
| homeostatic | 9dpa | 30.66788778 | 26.39613778 | 28.53201278 | -0.217358771 |
| homeostatic | 9dpa | 14.88294554 | 10.18496208 | 12.53395381 | -0.544442255 |
| homeostatic | 9dpa | 22.08565593 | 18.19935848 | 20.1425072 | -0.276931289 |
| homeostatic | 9dpa | 14.43194719 | 18.64149069 | 16.53671894 | 0.365845711 |
| homeostatic | 9dpa | 23.43317496 | 9.517095717 | 16.47513534 | -1.293374598 |
| homeostatic | 9dpa | 26.43030199 | 8.883315598 | 17.65680879 | -1.573484025 |
| homeostatic | 9dpa | 15.57996749 | 25.21195532 | 20.3959614 | 0.696734588 |
| homeostatic | 9dpa | 9.470965344 | 7.614270513 | 8.542617929 | -0.317902121 |
| homeostatic | 9dpa | 16.36936851 | 18.03029428 | 17.19983139 | 0.137316998 |
| homeostatic | 9dpa | 8.314599878 | 9.684062309 | 8.999331094 | 0.224254319 |
| homeostatic | 9dpa | 20.52274019 | 15.6948596 | 18.1087999 | -0.383781038 |
| homeostatic | 9dpa | 12.51961673 | 11.42140577 | 11.97051125 | -0.132307405 |
| homeostatic | 9dpa | 29.88059331 | 22.2066962 | 26.04364475 | -0.428119757 |
| homeostatic | 9dpa | 9.737479679 | 10.08474087 | 9.911110273 | 0.047899737 |
| homeostatic | 9dpa | 22.77541666 | 16.02879279 | 19.40210472 | -0.505070804 |
| homeostatic | 9dpa | 7.794937386 | 9.183162534 | 8.48904996 | 0.240976535 |
| homeostatic | 9dpa | 12.48004471 | 12.94425987 | 12.71215229 | 0.052869557 |
| homeostatic | 9dpa | 16.69282231 | 15.98996808 | 16.34139519 | -0.061936 |
| homeostatic | 9dpa | 8.568968645 | 28.34897387 | 18.45897126 | 1.723841687 |
| homeostatic | 9dpa | 11.12854821 | 9.898551667 | 10.51354994 | -0.168831527 |
| homeostatic | 9dpa | 33.77806201 | 32.7413632 | 33.25971261 | -0.04523635 |
| homeostatic | 9dpa | 23.90291254 | 100.4008786 | 62.15189558 | 2.069578576 |
| homeostatic | 9dpa | 39.22813242 | 16.30065997 | 27.7643962 | -1.266548932 |
| homeostatic | 9dpa | 10.57212079 | 10.68586186 | 10.62899133 | 0.020327731 |
| homeostatic | 9dpa | 9.459265974 | 27.6907158 | 18.57499089 | 1.551412616 |
| homeostatic | 9dpa | 19.47495936 | 10.51889527 | 14.99692731 | -0.884119516 |
| homeostatic | 9dpa | 33.14837871 | 11.854628 | 22.50150335 | -1.480543548 |
| homeostatic | 9dpa | 7.89247112 | 8.50469216 | 8.19858164 | 0.105551039 |
| homeostatic | 9dpa | 36.11654322 | 11.00153549 | 23.55903936 | -1.718319859 |
| homeostatic | 9dpa | 9.094093617 | 8.883315598 | 8.988704607 | -0.034723672 |

| | | | | | |
|---|---|---|---|---|---|
| homeostatic | 9dpa | 13.5112248 | 12.18856118 | 12.84989299 | -0.145210257 |
| homeostatic | 9dpa | 14.43194719 | 75.83350509 | 45.13272614 | 2.392178462 |
| homeostatic | 9dpa | 10.59846122 | 12.18283282 | 11.39064702 | 0.198482542 |
| homeostatic | 9dpa | 78.45626485 | 293.4897897 | 185.9730273 | 1.903311472 |
| homeostatic | 9dpa | 63.9981779 | 19.03419143 | 41.51618467 | -1.743259397 |
| homeostatic | 9dpa | 12.99156231 | 11.81207244 | 12.40181738 | -0.137136767 |
| homeostatic | 9dpa | 9.873587355 | 9.449657956 | 9.661622656 | -0.063089531 |
| homeostatic | 9dpa | 11.50045792 | 14.66871399 | 13.08458595 | 0.346759199 |
| homeostatic | 9dpa | 14.88294554 | 16.49758611 | 15.69026583 | 0.146776379 |
| homeostatic | 9dpa | 20.00700596 | 11.3071337 | 15.65706983 | -0.826587272 |
| homeostatic | 9dpa | 16.36936851 | 18.03029428 | 17.19983139 | 0.137316998 |
| homeostatic | 9dpa | 11.40676191 | 12.35552777 | 11.88114484 | 0.119557681 |
| homeostatic | 9dpa | 9.470965344 | 17.00520415 | 13.23808474 | 0.841828482 |
| homeostatic | 9dpa | 27.51089933 | 25.63471073 | 26.57280503 | -0.102949381 |
| homeostatic | 9dpa | 20.52042491 | 8.375697564 | 14.44806124 | -1.294656894 |
| homeostatic | 9dpa | 16.08539096 | 8.375697564 | 12.23054426 | -0.941770063 |
| homeostatic | 9dpa | 8.320029809 | 24.79777196 | 16.55890089 | 1.576342786 |
| homeostatic | 9dpa | 8.314599878 | 9.47354445 | 8.894072164 | 0.184285561 |
| homeostatic | 9dpa | 10.81603875 | 12.68946096 | 11.75274985 | 0.234659659 |
| homeostatic | 9dpa | 15.53072231 | 15.73615906 | 15.63344068 | 0.019087939 |
| homeostatic | 9dpa | 9.470965344 | 11.91833011 | 10.69464773 | 0.326359966 |
| homeostatic | 9dpa | 11.96318932 | 46.08325105 | 29.02322019 | 1.948117488 |
| homeostatic | 9dpa | 46.76962432 | 35.14379393 | 40.95670912 | -0.41340442 |
| homeostatic | 9dpa | 18.58139991 | 20.16948173 | 19.37544082 | 0.116969267 |
| homeostatic | 9dpa | 21.42245529 | 13.70200404 | 17.56222967 | -0.64408615 |
| homeostatic | 9dpa | 14.88294554 | 21.49797185 | 18.1904587 | 0.529262581 |
| homeostatic | 9dpa | 103.5327355 | 108.9585903 | 106.2456629 | 0.073155142 |
| homeostatic | 9dpa | 9.353924863 | 11.52069482 | 10.43730984 | 0.30418891 |
| homeostatic | 9dpa | 32.69738036 | 15.73615906 | 24.21676971 | -1.056193717 |
| homeostatic | 9dpa | 49.54895998 | 64.03525243 | 56.7921062 | 0.369479024 |
| homeostatic | 9dpa | 60.20827969 | 12.83512474 | 36.52170221 | -2.233091547 |
| homeostatic | 9dpa | 27.82137051 | 23.62414489 | 25.7227577 | -0.235488715 |
| homeostatic | 9dpa | 49.92017885 | 15.73615906 | 32.82816896 | -1.665884782 |
| homeostatic | 9dpa | 13.31204769 | 36.14494168 | 24.72849469 | 1.441825834 |
| homeostatic | 9dpa | 11.40676191 | 18.53329166 | 14.97002679 | 0.703371902 |
| homeostatic | 9dpa | 23.92637864 | 12.52952653 | 18.22795259 | -0.935822096 |
| homeostatic | 9dpa | 58.14232715 | 23.62414489 | 40.88323602 | -1.299104662 |
| homeostatic | 9dpa | 16.889031 | 75.83350509 | 46.36126805 | 2.166709469 |
| homeostatic | 9dpa | 25.20363088 | 85.75564595 | 55.47963841 | 1.76656913 |
| homeostatic | 9dpa | 12.85345297 | 9.684062309 | 11.26875764 | -0.405693966 |
| homeostatic | 9dpa | 27.0224496 | 73.9435735 | 50.48301155 | 1.452245005 |
| homeostatic | 9dpa | 41.11904702 | 31.17101722 | 36.14503212 | -0.401279657 |
| homeostatic | 9dpa | 12.99156231 | 15.02699324 | 14.00927777 | 0.212748739 |
| homeostatic | 9dpa | 12.85345297 | 17.53149211 | 15.19247254 | 0.44864985 |
| homeostatic | 9dpa | 27.7334327 | 24.33286924 | 26.03315097 | -0.188283992 |

| | | | | | |
|---|---|---|---|---|---|
| homeostatic | 9dpa | 83.80111962 | 50.42391064 | 67.11251513 | -0.731667726 |
| homeostatic | 9dpa | 11.69240608 | 10.01799549 | 10.85520079 | -0.218818618 |
| homeostatic | 9dpa | 10.1334186 | 9.183162534 | 9.658290568 | -0.137525313 |
| homeostatic | 9dpa | 10.1334186 | 10.15236068 | 10.14288964 | 0.001909448 |
| homeostatic | 9dpa | 13.75544967 | 18.55911952 | 16.15728459 | 0.428916075 |
| homeostatic | 9dpa | 52.69352212 | 145.1483083 | 98.92091523 | 1.462295865 |
| homeostatic | 9dpa | 8.346411154 | 14.17448693 | 11.26044904 | 0.765446975 |
| homeostatic | 9dpa | 15.33394389 | 15.59193563 | 15.46293976 | 0.022913394 |
| homeostatic | 9dpa | 25.46346213 | 10.86710665 | 18.16528439 | -1.228247015 |
| homeostatic | 9dpa | 8.902838564 | 9.684062309 | 9.293450437 | 0.126816563 |
| homeostatic | 9dpa | 11.96318932 | 9.449657956 | 10.70642364 | -0.339159733 |
| homeostatic | 9dpa | 54.30473045 | 40.33896346 | 47.32184696 | -0.429851836 |
| homeostatic | 9dpa | 15.80805664 | 9.517095717 | 12.66257618 | -0.727044314 |
| homeostatic | 9dpa | 13.35425785 | 29.38612011 | 21.37018898 | 1.140009836 |
| homeostatic | 9dpa | 13.52995049 | 9.183162534 | 11.35655651 | -0.556003922 |
| homeostatic | 9dpa | 29.76589108 | 21.18066312 | 25.4732771 | -0.491365837 |
| homeostatic | 9dpa | 15.07021228 | 21.2617304 | 18.16597134 | 0.496634188 |
| homeostatic | 9dpa | 16.08539096 | 17.41909786 | 16.75224441 | 0.113363192 |
| homeostatic | 9dpa | 140.0145841 | 89.74900826 | 114.8817962 | -0.64176572 |
| homeostatic | 9dpa | 8.624624859 | 26.5870441 | 17.60583448 | 1.623933603 |
| homeostatic | 9dpa | 10.81603875 | 20.55853038 | 15.68728457 | 0.927057223 |
| homeostatic | 9dpa | 12.20271039 | 23.85804761 | 18.030379 | 0.967726209 |
| homeostatic | 9dpa | 11.04945957 | 23.15166199 | 17.10056078 | 1.065418254 |
| homeostatic | 9dpa | 10.37296204 | 15.02699324 | 12.69997764 | 0.535598657 |
| homeostatic | 9dpa | 17.13793729 | 17.86542529 | 17.50168129 | 0.06112232 |
| homeostatic | 9dpa | 20.00700596 | 11.91833011 | 15.96266804 | -0.750471618 |
| homeostatic | 9dpa | 55.69829619 | 29.29393966 | 42.49611793 | -0.927293046 |
| homeostatic | 9dpa | 32.89426421 | 12.85642755 | 22.87534588 | -1.350088976 |
| homeostatic | 9dpa | 22.09891914 | 13.46576259 | 17.78234086 | -0.71540932 |
| homeostatic | 9dpa | 18.71643151 | 12.35552777 | 15.53597964 | -0.596818005 |
| homeostatic | 9dpa | 16.4146086 | 9.016195943 | 12.71540227 | -0.859115742 |
| homeostatic | 9dpa | 68.16235776 | 35.14379393 | 51.65307584 | -0.956635086 |
| homeostatic | 9dpa | 19.47495936 | 10.51889527 | 14.99692731 | -0.884119516 |
| homeostatic | 9dpa | 16.08539096 | 9.183162534 | 12.63427675 | -0.803517283 |
| homeostatic | 9dpa | 17.52746342 | 30.71089107 | 24.11917725 | 0.809441898 |
| homeostatic | 9dpa | 13.91068526 | 12.43664184 | 13.17366355 | -0.161481714 |
| homeostatic | 9dpa | 9.019966995 | 9.213416507 | 9.116691751 | 0.028670826 |
| homeostatic | 9dpa | 9.873587355 | 9.449657956 | 9.661622656 | -0.063089531 |
| homeostatic | 9dpa | 21.42245529 | 10.1583823 | 15.7904188 | -1.075734292 |
| homeostatic | 9dpa | 11.43257483 | 12.83512474 | 12.13384979 | 0.164002762 |
| homeostatic | 9dpa | 10.53870442 | 9.213416507 | 9.876060466 | -0.192708081 |
| homeostatic | 9dpa | 48.84827428 | 9.8510289 | 29.34965159 | -2.305541443 |
| homeostatic | 9dpa | 7.666971945 | 9.779142658 | 8.723057302 | 0.3446502 |
| homeostatic | 9dpa | 54.30473045 | 20.16948173 | 37.23710609 | -1.430767408 |
| homeostatic | 9dpa | 13.52995049 | 15.22854103 | 14.37924576 | 0.168632684 |

| | | | | | |
|---|---|---|---|---|---|
| homeostatic | 9dpa | 13.98094884 | 9.517095717 | 11.74902228 | -0.551890946 |
| homeostatic | 9dpa | 16.64005962 | 8.629506581 | 12.6347831 | -0.947604697 |
| homeostatic | 9dpa | 26.15790428 | 122.9031274 | 74.53051584 | 2.230064402 |
| homeostatic | 9dpa | 10.59846122 | 11.1033481 | 10.85090466 | 0.065474114 |
| homeostatic | 9dpa | 7.666971945 | 10.69593728 | 9.181454614 | 0.474255845 |
| homeostatic | 9dpa | 38.10936055 | 11.575831 | 24.84259577 | -1.719341505 |
| homeostatic | 9dpa | 18.36210454 | 15.35569418 | 16.85889936 | -0.25725057 |
| homeostatic | 9dpa | 10.37296204 | 10.86710665 | 10.62003435 | 0.065438511 |
| homeostatic | 9dpa | 18.26543316 | 28.82145677 | 23.54344496 | 0.65699106 |
| homeostatic | 9dpa | 36.72420908 | 83.83387206 | 60.27904057 | 1.190934321 |
| homeostatic | 9dpa | 9.613756109 | 11.854628 | 10.73419205 | 0.305784241 |
| homeostatic | 9dpa | 32.73873702 | 31.72612714 | 32.23243208 | -0.045701192 |
| homeostatic | 9dpa | 26.64143103 | 18.02044021 | 22.33093562 | -0.564792305 |
| homeostatic | 9dpa | 10.29390709 | 9.644742649 | 9.96932487 | -0.093777794 |
| homeostatic | 9dpa | 23.90447465 | 43.94090949 | 33.92269207 | 0.878293373 |
| homeostatic | 9dpa | 74.1512561 | 259.1974597 | 166.6743579 | 1.805755227 |
| homeostatic | 9dpa | 11.17274359 | 20.08052316 | 15.62663337 | 0.845887696 |
| homeostatic | 9dpa | 23.85075212 | 12.75703824 | 18.30389518 | -0.902143958 |
| homeostatic | 9dpa | 25.23742375 | 15.35569418 | 20.29655897 | -0.716252063 |
| homeostatic | 9dpa | 31.15993497 | 13.95949594 | 22.55971546 | -1.158663983 |
| homeostatic | 9dpa | 26.38340346 | 11.854628 | 19.11901573 | -1.151392984 |
| homeostatic | 9dpa | 14.81038103 | 27.40400807 | 21.10719455 | 0.88782902 |
| homeostatic | 9dpa | 10.57212079 | 19.2894853 | 14.93080305 | 0.868095401 |
| homeostatic | 9dpa | 10.14746287 | 14.35912687 | 12.25329487 | 0.501807355 |
| homeostatic | 9dpa | 8.79446782 | 39.59420667 | 24.19433724 | 2.168133281 |
| homeostatic | 9dpa | 16.36936851 | 30.23890546 | 23.30413698 | 0.885442216 |
| homeostatic | 9dpa | 33.51823076 | 18.64149069 | 26.07986073 | -0.848451724 |
| homeostatic | 9dpa | 25.51475808 | 18.66307446 | 22.08891627 | -0.450467139 |
| homeostatic | 9dpa | 24.48280605 | 10.65997872 | 17.57139238 | -1.199858389 |
| homeostatic | 9dpa | 11.43257483 | 12.83512474 | 12.13384979 | 0.164002762 |
| homeostatic | 9dpa | 13.5112248 | 37.56239037 | 25.53680759 | 1.475138843 |
| homeostatic | 9dpa | 9.429367116 | 25.67024948 | 17.5498083 | 1.444406643 |
| homeostatic | 9dpa | 16.10953726 | 23.87622259 | 19.99287993 | 0.569391576 |
| homeostatic | 9dpa | 9.094093617 | 8.268450711 | 8.681272164 | -0.137054283 |
| homeostatic | 9dpa | 9.613756109 | 19.37179881 | 14.49277746 | 1.010857308 |
| homeostatic | 9dpa | 14.43194719 | 18.64149069 | 16.53671894 | 0.365845711 |
| homeostatic | 9dpa | 11.95145627 | 28.42660991 | 20.18903309 | 1.248075774 |
| homeostatic | 9dpa | 10.29390709 | 15.59193563 | 12.94292136 | 0.600142499 |
| homeostatic | 9dpa | 42.61934405 | 96.26343554 | 69.44138979 | 1.174553713 |
| homeostatic | 9dpa | 13.98094884 | 15.82817708 | 14.90456296 | 0.177746454 |
| homeostatic | 9dpa | 16.36936851 | 15.11945273 | 15.74441062 | -0.114460399 |
| homeostatic | 9dpa | 16.97103601 | 30.71089107 | 23.84096354 | 0.856002739 |
| homeostatic | 9dpa | 11.68497562 | 21.03779053 | 16.36138307 | 0.851186973 |
| homeostatic | 9dpa | 112.5757467 | 47.97891867 | 80.27733266 | -1.232294289 |
| homeostatic | 9dpa | 10.59846122 | 16.53690142 | 13.56768132 | 0.640087273 |

| | | | | | |
|---|---|---|---|---|---|
| homeostatic | 9dpa | 30.66008705 | 41.68699962 | 36.17354334 | 0.442765128 |
| homeostatic | 9dpa | 58.06445593 | 68.96957078 | 63.51701335 | 0.248768713 |
| homeostatic | 9dpa | 20.2668372 | 18.70025825 | 19.48354773 | -0.113834781 |
| homeostatic | 9dpa | 18.71643151 | 12.68946096 | 15.70294624 | -0.558433259 |
| homeostatic | 9dpa | 12.24140303 | 23.83666023 | 18.03903163 | 0.960658341 |
| homeostatic | 9dpa | 14.18889896 | 36.61742458 | 25.40316177 | 1.368520825 |
| homeostatic | 9dpa | 32.17078193 | 15.22854103 | 23.69966148 | -1.079174321 |
| homeostatic | 9dpa | 55.64274103 | 18.03029428 | 36.83651765 | -1.627659874 |
| homeostatic | 9dpa | 14.29071854 | 7.614270513 | 10.95249453 | -0.909316142 |
| homeostatic | 9dpa | 28.65601163 | 10.4061697 | 19.53109066 | -1.461768074 |
| homeostatic | 9dpa | 15.33004353 | 17.11349965 | 16.22177159 | 0.156554574 |
| homeostatic | 9dpa | 25.98312462 | 26.5870441 | 26.28508436 | 0.031711629 |
| homeostatic | 9dpa | 11.04945957 | 12.69045085 | 11.86995521 | 0.197354835 |
| homeostatic | 9dpa | 209.7889169 | 316.0445723 | 262.9167446 | 0.591354294 |
| homeostatic | 9dpa | 20.80007452 | 33.25095104 | 27.02551278 | 0.677612248 |
| homeostatic | 9dpa | 10.29390709 | 8.375697564 | 9.334802327 | -0.297427509 |
| homeostatic | 9dpa | 10.59846122 | 11.67521479 | 11.136838 | 0.137055342 |
| homeostatic | 9dpa | 14.43194719 | 15.73615906 | 15.08405313 | 0.122936296 |
| homeostatic | 9dpa | 22.60531842 | 16.80790144 | 19.70660993 | -0.429769991 |
| homeostatic | 9dpa | 22.08565593 | 12.28455534 | 17.18510563 | -0.8460821 |
| homeostatic | 9dpa | 99.32238471 | 16.49758611 | 57.90998541 | -2.591124528 |
| homeostatic | 9dpa | 12.85345297 | 12.99327969 | 12.92336633 | 0.014236451 |
| homeostatic | 9dpa | 22.32441831 | 23.37532281 | 22.84987056 | 0.067262763 |
| homeostatic | 9dpa | 28.56543568 | 8.50469216 | 18.53506392 | -1.747310343 |
| homeostatic | 9dpa | 27.0224496 | 21.20475712 | 24.11360336 | -0.347840123 |
| homeostatic | 9dpa | 28.84126833 | 17.36452552 | 23.10289692 | -0.72958166 |
| homeostatic | 9dpa | 10.01569338 | 21.7342133 | 15.87495334 | 1.118814 |
| homeostatic | 9dpa | 22.4507318 | 30.18389814 | 26.31731497 | 0.424225499 |
| homeostatic | 9dpa | 7.89247112 | 55.26822462 | 31.58034787 | 2.799881 |
| homeostatic | 9dpa | 15.02354008 | 13.70568692 | 14.3646135 | -0.132335341 |
| homeostatic | 9dpa | 51.85494349 | 33.09265465 | 42.47379907 | -0.651424194 |
| homeostatic | 9dpa | 22.32441831 | 29.03182977 | 25.67812404 | 0.376800816 |
| homeostatic | 9dpa | 10.57212079 | 28.42660991 | 19.49936535 | 1.427641389 |
| homeostatic | 9dpa | 8.346411154 | 14.17448693 | 11.26044904 | 0.765446975 |
| homeostatic | 9dpa | 9.019966995 | 14.35912687 | 11.68954693 | 0.671489649 |
| homeostatic | 9dpa | 9.019966995 | 18.89931591 | 13.95964145 | 1.065046157 |
| homeostatic | 9dpa | 28.32160584 | 39.59420667 | 33.95790625 | 0.48315412 |
| homeostatic | 9dpa | 13.03471337 | 12.94425987 | 12.98948662 | -0.009898745 |
| homeostatic | 9dpa | 31.15993497 | 9.517095717 | 20.33851535 | -1.70635523 |
| homeostatic | 9dpa | 9.706701443 | 10.39033907 | 10.04852026 | 0.095594486 |
| homeostatic | 9dpa | 16.62919976 | 16.49758611 | 16.56339293 | -0.011955758 |
| homeostatic | 9dpa | 13.30445132 | 19.37179881 | 16.33812506 | 0.540665428 |
| homeostatic | 9dpa | 22.86514967 | 37.94779101 | 30.40647034 | 0.730831179 |
| homeostatic | 9dpa | 17.81443481 | 35.27945338 | 26.5469441 | 0.984520733 |
| homeostatic | 9dpa | 25.70690593 | 7.614270513 | 16.66058822 | -1.757157151 |

| | | | | | |
|---|---|---|---|---|---|
| homeostatic | 9dpa | 23.92637864 | 12.22392832 | 18.07515348 | -0.971519408 |
| homeostatic | 9dpa | 8.568968645 | 19.03567628 | 13.80232246 | 1.148772755 |
| homeostatic | 9dpa | 28.26181979 | 10.51889527 | 19.39035753 | -1.419520377 |
| homeostatic | 9dpa | 34.11212222 | 9.47354445 | 21.79283333 | -1.851996936 |
| homeostatic | 9dpa | 24.94379963 | 12.94425987 | 18.94402975 | -0.946973021 |
| homeostatic | 9dpa | 45.34883394 | 23.04138963 | 34.19511178 | -0.974789595 |
| homeostatic | 9dpa | 19.41340289 | 15.30239509 | 17.35789899 | -0.342331228 |
| homeostatic | 9dpa | 19.41340289 | 8.977175058 | 14.19528897 | -1.111944506 |
| homeostatic | 9dpa | 27.28228085 | 17.00938432 | 22.14583259 | -0.681508984 |
| homeostatic | 9dpa | 25.70066904 | 8.629506581 | 17.16508781 | -1.575892796 |
| homeostatic | 9dpa | 71.0388381 | 33.39331831 | 52.2160782 | -1.085915105 |
| homeostatic | 9dpa | 12.75737904 | 23.15166199 | 17.95452052 | 0.860616152 |
| homeostatic | 9dpa | 7.666971945 | 46.53956543 | 27.10326869 | 2.599151327 |
| homeostatic | 9dpa | 37.76815742 | 22.03959008 | 29.90387375 | -0.774045235 |
| homeostatic | 9dpa | 31.69941204 | 19.03419143 | 25.36680174 | -0.733634084 |
| homeostatic | 9dpa | 16.36936851 | 45.35835819 | 30.86386335 | 1.470355778 |
| homeostatic | 9dpa | 26.15790428 | 9.016195943 | 17.58705011 | -1.53276702 |
| homeostatic | 9dpa | 14.43194719 | 13.70200404 | 14.06697561 | -0.07609342 |
| homeostatic | 9dpa | 20.58781418 | 16.52969256 | 18.55875337 | -0.313686993 |
| homeostatic | 9dpa | 33.37645296 | 65.72673493 | 49.55159395 | 0.972102972 |
| homeostatic | 9dpa | 89.02838564 | 44.31174017 | 66.6700629 | -1.007319218 |
| homeostatic | 9dpa | 10.39324985 | 88.62348034 | 49.50836509 | 3.091526138 |
| homeostatic | 9dpa | 26.38340346 | 147.6039345 | 86.99366898 | 2.482949572 |
| homeostatic | 9dpa | 16.1363949 | 16.50230324 | 16.31934907 | 0.030705419 |
| homeostatic | 9dpa | 14.97605366 | 8.68226276 | 11.82915821 | -0.781039193 |
| homeostatic | 9dpa | 92.89050323 | 147.8789887 | 120.3847459 | 0.672763214 |
| homeostatic | 9dpa | 31.69941204 | 7.86807953 | 19.78374578 | -2.011397381 |
| homeostatic | 9dpa | 79.82084121 | 38.09877636 | 58.95980879 | -1.065776511 |
| homeostatic | 9dpa | 13.75544967 | 7.614270513 | 10.68486009 | -0.855670647 |
| homeostatic | 9dpa | 11.04945957 | 14.36311578 | 12.70628767 | 0.373977429 |
| homeostatic | 9dpa | 24.43884197 | 9.167946242 | 16.80339411 | -1.420297134 |
| homeostatic | 9dpa | 11.72595709 | 13.19806889 | 12.46201299 | 0.168333844 |
| homeostatic | 9dpa | 18.03993399 | 13.70568692 | 15.87281046 | -0.398091733 |
| homeostatic | 9dpa | 9.613756109 | 22.87442304 | 16.24408957 | 1.252353791 |
| homeostatic | 9dpa | 18.03993399 | 14.97473201 | 16.507333 | -0.270291368 |
| homeostatic | 9dpa | 26.15790428 | 14.46711397 | 20.31250913 | -0.855767673 |
| homeostatic | 9dpa | 13.75544967 | 35.39245836 | 24.57395401 | 1.358874047 |
| homeostatic | 9dpa | 44.4311431 | 59.64511902 | 52.03813106 | 0.424665101 |
| homeostatic | 9dpa | 9.019966995 | 9.449657956 | 9.234812475 | 0.065189682 |
| homeostatic | 9dpa | 15.84970602 | 15.22854103 | 15.53912352 | -0.058209835 |
| homeostatic | 9dpa | 26.50278711 | 15.8618262 | 21.18230665 | -0.737932549 |
| homeostatic | 9dpa | 11.07835447 | 21.31995744 | 16.19915595 | 0.944282628 |
| homeostatic | 9dpa | 18.70784973 | 22.37352327 | 20.5406865 | 0.260008057 |
| homeostatic | 9dpa | 10.82396039 | 23.85804761 | 17.341004 | 1.138061591 |
| homeostatic | 9dpa | 13.31204769 | 25.88851974 | 19.60028372 | 0.959989231 |

| | | | | | |
|---|---|---|---|---|---|
| homeostatic | 9dpa | 9.459265974 | 19.55828532 | 14.50877565 | 1.047124117 |
| homeostatic | 9dpa | 16.62919976 | 26.9738971 | 21.80154843 | 0.697818059 |
| homeostatic | 9dpa | 21.87341996 | 44.67403193 | 33.27372594 | 1.027387054 |
| homeostatic | 9dpa | 12.40245462 | 13.95949594 | 13.18097528 | 0.168455864 |
| homeostatic | 9dpa | 20.41779483 | 10.85282845 | 15.63531164 | -0.903872747 |
| homeostatic | 9dpa | 7.794937386 | 16.50230324 | 12.14862031 | 1.079737205 |
| homeostatic | 9dpa | 9.353924863 | 9.137124615 | 9.245524739 | -0.034699636 |
| homeostatic | 9dpa | 97.95637982 | 12.99327969 | 55.47482975 | -2.914172662 |
| homeostatic | 9dpa | 15.33004353 | 17.86542529 | 16.59773441 | 0.223140194 |
| homeostatic | 9dpa | 14.74532637 | 31.72365239 | 23.23448938 | 1.107299537 |
| homeostatic | 9dpa | 30.89338696 | 113.8683784 | 72.38088266 | 1.881302229 |
| homeostatic | 9dpa | 45.32533415 | 23.62414489 | 34.47473952 | -0.940357989 |
| homeostatic | 9dpa | 11.12854821 | 18.19935848 | 14.66395334 | 0.712832022 |
| homeostatic | 9dpa | 21.90941183 | 20.08052316 | 20.99496749 | -0.125201476 |
| homeostatic | 9dpa | 18.91853195 | 17.00520415 | 17.96186805 | -0.153735812 |
| homeostatic | 9dpa | 75.61089264 | 33.92140109 | 54.76614687 | -1.157518299 |
| homeostatic | 9dpa | 10.82396039 | 8.375697564 | 9.599828979 | -0.372695188 |
| homeostatic | 9dpa | 29.76589108 | 19.25268711 | 24.5092891 | -0.631226278 |
| homeostatic | 9dpa | 174.0036772 | 57.18368837 | 115.5936828 | -1.603485275 |
| homeostatic | 9dpa | 21.35474318 | 10.39033907 | 15.87254112 | -1.042443937 |
| homeostatic | 9dpa | 18.28068132 | 36.19566777 | 27.23817454 | 0.989522141 |
| homeostatic | 9dpa | 291.3449339 | 172.3363226 | 231.8406283 | -0.75764442 |
| homeostatic | 9dpa | 18.94193069 | 14.21330496 | 16.57761782 | -0.415941722 |
| homeostatic | 9dpa | 14.43194719 | 9.8510289 | 12.14148805 | -0.548045169 |
| homeostatic | 9dpa | 55.91611505 | 40.47687591 | 48.19649548 | -0.466274284 |
| homeostatic | 9dpa | 18.64031824 | 29.29393966 | 23.96712895 | 0.652783824 |
| homeostatic | 9dpa | 18.91853195 | 19.25268711 | 19.08560953 | 0.023843542 |
| homeostatic | 9dpa | 19.41340289 | 30.23890546 | 24.82615417 | 0.639910084 |
| homeostatic | 9dpa | 26.15790428 | 8.68226276 | 17.42008352 | -1.587037528 |
| homeostatic | 9dpa | 15.33004353 | 9.016195943 | 12.17311973 | -0.761141426 |
| homeostatic | 9dpa | 16.64005962 | 9.517095717 | 13.07857767 | -0.801075258 |
| homeostatic | 9dpa | 15.58987477 | 54.80300147 | 35.19643812 | 1.813415101 |
| homeostatic | 9dpa | 82.45249984 | 33.00460647 | 57.72855315 | -1.322385809 |
| homeostatic | 9dpa | 48.03132425 | 8.849229351 | 28.4402768 | -2.436113168 |
| homeostatic | 9dpa | 14.18889896 | 12.94425987 | 13.56657942 | -0.132326585 |
| homeostatic | 9dpa | 19.47495936 | 20.16948173 | 19.82222055 | 0.049217856 |
| homeostatic | 9dpa | 12.40245462 | 46.45092762 | 29.42669112 | 1.902622865 |
| homeostatic | 9dpa | 7.441472771 | 9.47354445 | 8.45750861 | 0.341716517 |
| homeostatic | 9dpa | 15.33394389 | 35.27945338 | 25.30669863 | 1.200542949 |
| homeostatic | 9dpa | 10.37296204 | 38.27813376 | 24.3255479 | 1.881656754 |
| homeostatic | 9dpa | 10.01569338 | 27.66518286 | 18.84043812 | 1.466522215 |
| homeostatic | 9dpa | 49.11183701 | 26.92402054 | 38.01792878 | -0.871142155 |
| homeostatic | 9dpa | 25.79209241 | 17.72469607 | 21.75839424 | -0.542908748 |
| homeostatic | 9dpa | 143.5392183 | 374.553187 | 259.0462027 | 1.383283101 |
| homeostatic | 9dpa | 10.57212079 | 9.137124615 | 9.854622705 | -0.210322487 |

| | | | | | |
|---|---|---|---|---|---|
| homeostatic | 9dpa | 22.34548717 | 12.83512474 | 17.59030596 | -0.802811376 |

| lfcSE | stat | pvalue | padj |
|---|---|---|---|
| 0.074329182 | 41.83159489 | 0 | 0 |
| 0.142722046 | 38.03384133 | 0 | 0 |
| 0.187177379 | 31.83390238 | 2.20E-222 | 2.98E-218 |
| 0.147963895 | 31.44669579 | 4.66E-217 | 4.73E-213 |
| 0.162730067 | 28.07450893 | 2.01E-173 | 1.63E-169 |
| 0.092893518 | 27.66906871 | 1.65E-168 | 1.12E-164 |
| 0.207800436 | 24.7426072 | 3.72E-135 | 2.16E-131 |
| 0.274027009 | 24.54333243 | 5.10E-133 | 2.59E-129 |
| 0.105753025 | 24.1899041 | 2.84E-129 | 1.28E-125 |
| 0.136486146 | 23.84459416 | 1.15E-125 | 4.68E-122 |
| 0.11010599 | 23.02543465 | 2.59E-117 | 9.58E-114 |
| 0.274507401 | 22.58484818 | 6.11E-113 | 2.07E-109 |
| 0.228347947 | 21.93610927 | 1.18E-106 | 3.68E-103 |
| 0.151150707 | 21.64775537 | 6.38E-104 | 1.85E-100 |
| 0.165088943 | 21.26297393 | 2.50E-100 | 6.78E-97 |
| 0.143751578 | 21.18022026 | 1.45E-99 | 3.69E-96 |
| 0.359504384 | 20.42535128 | 9.95E-93 | 2.38E-89 |
| 0.105906329 | 20.36922916 | 3.14E-92 | 7.08E-89 |
| 0.109211408 | 20.12310319 | 4.63E-90 | 9.91E-87 |
| 0.105967101 | -19.0268774 | 1.02E-80 | 2.08E-77 |
| 0.074430879 | 18.95496789 | 4.02E-80 | 7.78E-77 |
| 0.304560188 | 18.85547202 | 2.65E-79 | 4.90E-76 |
| 0.154699801 | 18.36328276 | 2.58E-75 | 4.57E-72 |
| 0.117233017 | 18.35225268 | 3.17E-75 | 5.37E-72 |
| 0.165053802 | 18.28620765 | 1.07E-74 | 1.73E-71 |
| 0.185333211 | 18.22422888 | 3.32E-74 | 5.18E-71 |
| 0.176963136 | 18.09146679 | 3.72E-73 | 5.60E-70 |
| 0.097947527 | 17.74068352 | 2.03E-70 | 2.95E-67 |
| 0.189177064 | 17.48395406 | 1.90E-68 | 2.66E-65 |
| 0.186781611 | 17.13272958 | 8.46E-66 | 1.15E-62 |
| 0.136229089 | 17.03260615 | 4.71E-65 | 6.17E-62 |
| 0.205160473 | 16.7952304 | 2.64E-63 | 3.36E-60 |
| 0.139720785 | 16.62127105 | 4.89E-62 | 6.02E-59 |
| 0.20491905 | 16.61486132 | 5.44E-62 | 6.51E-59 |
| 0.08023632 | 16.56789707 | 1.19E-61 | 1.38E-58 |
| 0.07299659 | 16.555411 | 1.46E-61 | 1.65E-58 |
| 0.075353528 | 16.27836424 | 1.41E-59 | 1.54E-56 |
| 0.17887524 | 16.10637127 | 2.30E-58 | 2.46E-55 |
| 0.070817344 | 16.01295678 | 1.04E-57 | 1.08E-54 |
| 0.202098107 | 15.83711509 | 1.73E-56 | 1.75E-53 |
| 0.196126218 | 15.72646194 | 9.96E-56 | 9.88E-53 |
| 0.139435288 | 15.69337353 | 1.68E-55 | 1.63E-52 |
| 0.405225396 | 15.62016699 | 5.31E-55 | 5.02E-52 |
| 0.13877709 | 15.61184441 | 6.05E-55 | 5.59E-52 |

| | | | |
|---|---|---|---|
| 0.172241651 | 15.53146372 | 2.12E-54 | 1.92E-51 |
| 0.161592755 | 15.36937123 | 2.63E-53 | 2.32E-50 |
| 0.197576852 | 15.31162464 | 6.39E-53 | 5.53E-50 |
| 0.130636038 | 15.22121604 | 2.56E-52 | 2.17E-49 |
| 0.2644534 | 15.14888819 | 7.71E-52 | 6.39E-49 |
| 0.229034839 | 15.01496067 | 5.86E-51 | 4.76E-48 |
| 0.060420481 | 14.48076778 | 1.60E-47 | 1.28E-44 |
| 0.066370001 | 14.32023893 | 1.64E-46 | 1.28E-43 |
| 0.071982207 | 14.29826304 | 2.24E-46 | 1.70E-43 |
| 0.084852775 | -14.29771128 | 2.26E-46 | 1.70E-43 |
| 0.09239052 | 14.28674752 | 2.65E-46 | 1.96E-43 |
| 0.079815867 | 14.06725321 | 6.04E-45 | 4.38E-42 |
| 0.144868275 | 14.01524205 | 1.26E-44 | 8.97E-42 |
| 0.160466665 | 13.96477648 | 2.56E-44 | 1.79E-41 |
| 0.129732328 | 13.89569886 | 6.73E-44 | 4.64E-41 |
| 0.116746448 | 13.54700425 | 8.25E-42 | 5.59E-39 |
| 0.281037082 | 13.53855172 | 9.26E-42 | 6.17E-39 |
| 0.094246416 | 13.4949587 | 1.67E-41 | 1.10E-38 |
| 0.029916291 | 13.48618777 | 1.89E-41 | 1.22E-38 |
| 0.113710586 | -13.40024342 | 6.03E-41 | 3.83E-38 |
| 0.132938427 | 13.39913311 | 6.12E-41 | 3.83E-38 |
| 0.478957004 | 13.34665169 | 1.24E-40 | 7.63E-38 |
| 0.298951689 | 13.31959082 | 1.78E-40 | 1.08E-37 |
| 0.10510206 | -13.25434334 | 4.26E-40 | 2.55E-37 |
| 0.185941095 | 13.24999977 | 4.51E-40 | 2.66E-37 |
| 0.11565348 | 13.24643441 | 4.73E-40 | 2.75E-37 |
| 0.139561479 | 13.0177129 | 9.70E-39 | 5.56E-36 |
| 0.232525063 | 12.92101892 | 3.43E-38 | 1.91E-35 |
| 0.341785463 | 12.92090539 | 3.43E-38 | 1.91E-35 |
| 0.05663174 | 12.89552652 | 4.77E-38 | 2.62E-35 |
| 0.559211526 | 12.73954251 | 3.56E-37 | 1.93E-34 |
| 0.116467103 | 12.64512091 | 1.19E-36 | 6.37E-34 |
| 0.058566408 | 12.52388442 | 5.53E-36 | 2.91E-33 |
| 0.219307677 | 12.52301087 | 5.59E-36 | 2.91E-33 |
| 0.118500025 | 12.48500384 | 9.01E-36 | 4.64E-33 |
| 0.264599344 | 12.46413275 | 1.17E-35 | 5.95E-33 |
| 0.040949009 | -12.27425493 | 1.25E-34 | 6.25E-32 |
| 0.161373487 | 12.2082272 | 2.81E-34 | 1.39E-31 |
| 0.177247536 | 12.14387448 | 6.18E-34 | 3.03E-31 |
| 0.702426744 | 12.09422502 | 1.13E-33 | 5.48E-31 |
| 0.097007159 | 12.09107805 | 1.18E-33 | 5.63E-31 |
| 0.076494589 | 12.05474683 | 1.83E-33 | 8.66E-31 |
| 1.05798681 | 11.98939993 | 4.04E-33 | 1.89E-30 |
| 0.128851615 | 11.88124002 | 1.48E-32 | 6.85E-30 |
| 0.108987688 | 11.87676729 | 1.56E-32 | 7.14E-30 |

| | | | |
|---|---|---|---|
| 0.136973957 | -11.85219118 | 2.10E-32 | 9.47E-30 |
| 0.147895984 | 11.75666154 | 6.53E-32 | 2.92E-29 |
| 0.327923664 | 11.69677956 | 1.32E-31 | 5.85E-29 |
| 0.155564979 | 11.57893571 | 5.27E-31 | 2.30E-28 |
| 0.206526919 | 11.48754574 | 1.52E-30 | 6.59E-28 |
| 0.335610921 | 11.460492 | 2.08E-30 | 8.92E-28 |
| 0.135880003 | 11.45149921 | 2.31E-30 | 9.79E-28 |
| 0.182619902 | 11.37036802 | 5.87E-30 | 2.46E-27 |
| 0.361545242 | 11.24169564 | 2.54E-29 | 1.06E-26 |
| 0.309395251 | 11.22544763 | 3.06E-29 | 1.26E-26 |
| 0.087454947 | 11.19318162 | 4.40E-29 | 1.79E-26 |
| 0.086512882 | -11.19190355 | 4.47E-29 | 1.80E-26 |
| 0.248847899 | 11.18352514 | 4.91E-29 | 1.96E-26 |
| 0.243441209 | 11.14846463 | 7.29E-29 | 2.88E-26 |
| 0.053558477 | 11.14585851 | 7.50E-29 | 2.93E-26 |
| 0.255464204 | 11.1397952 | 8.03E-29 | 3.11E-26 |
| 0.300579777 | 11.06083004 | 1.94E-28 | 7.41E-26 |
| 0.087024365 | 11.06048193 | 1.95E-28 | 7.41E-26 |
| 0.42627228 | 10.99568653 | 4.01E-28 | 1.51E-25 |
| 0.186926653 | 10.97028062 | 5.31E-28 | 1.98E-25 |
| 0.128431494 | 10.96187741 | 5.83E-28 | 2.15E-25 |
| 0.374190719 | 10.96140501 | 5.86E-28 | 2.15E-25 |
| 0.140145531 | 10.91056495 | 1.03E-27 | 3.73E-25 |
| 0.081621049 | -10.87493162 | 1.52E-27 | 5.46E-25 |
| 0.28128542 | 10.84421787 | 2.12E-27 | 7.58E-25 |
| 0.327447399 | 10.84008161 | 2.22E-27 | 7.86E-25 |
| 0.186367631 | 10.8179416 | 2.83E-27 | 9.92E-25 |
| 0.120574905 | 10.80629164 | 3.21E-27 | 1.12E-24 |
| 0.238192084 | 10.7914284 | 3.78E-27 | 1.30E-24 |
| 0.33884826 | 10.77827019 | 4.36E-27 | 1.49E-24 |
| 0.109205653 | 10.77574502 | 4.48E-27 | 1.52E-24 |
| 0.112490873 | -10.75696903 | 5.49E-27 | 1.85E-24 |
| 0.511665967 | 10.74437069 | 6.30E-27 | 2.10E-24 |
| 0.215118602 | 10.72673228 | 7.62E-27 | 2.52E-24 |
| 0.106492272 | 10.72178398 | 8.04E-27 | 2.64E-24 |
| 0.184787011 | 10.69664159 | 1.06E-26 | 3.41E-24 |
| 0.248732724 | 10.69660078 | 1.06E-26 | 3.41E-24 |
| 0.142507115 | 10.69472895 | 1.08E-26 | 3.45E-24 |
| 0.175309971 | 10.59322333 | 3.20E-26 | 1.02E-23 |
| 0.292115816 | 10.57707867 | 3.81E-26 | 1.20E-23 |
| 0.151580998 | 10.57307057 | 3.97E-26 | 1.24E-23 |
| 0.160349581 | 10.5523828 | 4.95E-26 | 1.54E-23 |
| 0.063816837 | -10.50820231 | 7.92E-26 | 2.44E-23 |
| 0.101262284 | -10.47406004 | 1.14E-25 | 3.47E-23 |
| 0.093803404 | -10.37972132 | 3.07E-25 | 9.30E-23 |

| | | | |
|---|---|---|---|
| 0.140446102 | -10.34723241 | 4.31E-25 | 1.30E-22 |
| 0.160319494 | 10.31542887 | 6.00E-25 | 1.79E-22 |
| 0.0560351 | 10.27484405 | 9.15E-25 | 2.72E-22 |
| 0.052040207 | 10.25962618 | 1.07E-24 | 3.16E-22 |
| 0.242184911 | 10.2352157 | 1.38E-24 | 4.03E-22 |
| 0.675757075 | 10.22746566 | 1.49E-24 | 4.34E-22 |
| 0.046525481 | -10.2263551 | 1.51E-24 | 4.36E-22 |
| 1.068472187 | 10.19852233 | 2.01E-24 | 5.76E-22 |
| 0.173757547 | 10.19660019 | 2.05E-24 | 5.84E-22 |
| 0.071100855 | -10.13938081 | 3.69E-24 | 1.04E-21 |
| 0.603751045 | 10.08664747 | 6.33E-24 | 1.77E-21 |
| 0.168622695 | 10.07579136 | 7.07E-24 | 1.97E-21 |
| 0.339227622 | 10.06795973 | 7.65E-24 | 2.12E-21 |
| 0.229097271 | 10.04700934 | 9.47E-24 | 2.60E-21 |
| 0.154405229 | 10.00464493 | 1.45E-23 | 3.97E-21 |
| 0.051682604 | -9.99880633 | 1.54E-23 | 4.18E-21 |
| 0.211466124 | 9.989587996 | 1.69E-23 | 4.56E-21 |
| 0.762333094 | 9.964603972 | 2.18E-23 | 5.82E-21 |
| 0.066157503 | 9.955659095 | 2.38E-23 | 6.33E-21 |
| 0.19333488 | 9.940999305 | 2.76E-23 | 7.29E-21 |
| 0.42095776 | 9.91103066 | 3.73E-23 | 9.78E-21 |
| 0.158592449 | 9.820335214 | 9.20E-23 | 2.40E-20 |
| 0.232118475 | 9.817055908 | 9.51E-23 | 2.46E-20 |
| 0.148508628 | 9.811580177 | 1.00E-22 | 2.58E-20 |
| 0.197657456 | 9.794823241 | 1.19E-22 | 3.03E-20 |
| 0.268219394 | 9.78946084 | 1.25E-22 | 3.18E-20 |
| 0.112965285 | 9.732221939 | 2.20E-22 | 5.55E-20 |
| 0.18819358 | 9.69679345 | 3.11E-22 | 7.81E-20 |
| 0.092819588 | -9.687891008 | 3.39E-22 | 8.47E-20 |
| 0.222079362 | 9.585230873 | 9.23E-22 | 2.29E-19 |
| 0.149743339 | 9.561862673 | 1.16E-21 | 2.85E-19 |
| 0.105476533 | 9.550478687 | 1.29E-21 | 3.16E-19 |
| 0.179905518 | 9.531877486 | 1.54E-21 | 3.76E-19 |
| 0.142764183 | 9.484181795 | 2.44E-21 | 5.91E-19 |
| 0.046970564 | 9.479675834 | 2.55E-21 | 6.14E-19 |
| 0.141349163 | -9.452778893 | 3.30E-21 | 7.89E-19 |
| 0.159741597 | 9.44172058 | 3.67E-21 | 8.72E-19 |
| 0.241400374 | 9.43055603 | 4.08E-21 | 9.64E-19 |
| 0.195389168 | 9.401153382 | 5.40E-21 | 1.27E-18 |
| 0.137079311 | 9.365473296 | 7.57E-21 | 1.77E-18 |
| 0.107172254 | 9.300970781 | 1.39E-20 | 3.23E-18 |
| 0.21837935 | 9.277692157 | 1.73E-20 | 4.00E-18 |
| 0.154196706 | 9.243006299 | 2.40E-20 | 5.51E-18 |
| 0.061569152 | 9.24035281 | 2.46E-20 | 5.61E-18 |
| 0.145301561 | 9.221189482 | 2.94E-20 | 6.67E-18 |

| | | | |
|---|---|---|---|
| 0.064375991 | 9.209144141 | 3.29E-20 | 7.43E-18 |
| 0.129605383 | 9.195970332 | 3.72E-20 | 8.35E-18 |
| 0.407346955 | 9.182280899 | 4.22E-20 | 9.43E-18 |
| 0.132800796 | 9.149659216 | 5.71E-20 | 1.27E-17 |
| 0.268617273 | 9.11094315 | 8.17E-20 | 1.80E-17 |
| 1.145860837 | 9.068187849 | 1.21E-19 | 2.66E-17 |
| 0.168992708 | 9.005598626 | 2.14E-19 | 4.69E-17 |
| 0.12300854 | 8.981614102 | 2.67E-19 | 5.80E-17 |
| 0.065571426 | 8.978493284 | 2.74E-19 | 5.94E-17 |
| 1.100879095 | 8.872844742 | 7.13E-19 | 1.53E-16 |
| 0.126949218 | 8.863304051 | 7.77E-19 | 1.66E-16 |
| 0.122319483 | 8.856490188 | 8.26E-19 | 1.76E-16 |
| 0.06277445 | 8.84754369 | 8.95E-19 | 1.89E-16 |
| 0.508736668 | 8.837402844 | 9.80E-19 | 2.06E-16 |
| 0.314262989 | 8.803382918 | 1.33E-18 | 2.78E-16 |
| 0.074818068 | -8.795055362 | 1.43E-18 | 2.98E-16 |
| 0.906058298 | 8.794148239 | 1.44E-18 | 2.99E-16 |
| 0.096040394 | -8.793745501 | 1.45E-18 | 2.99E-16 |
| 0.114301891 | -8.79082327 | 1.48E-18 | 3.05E-16 |
| 0.19487234 | -8.78660352 | 1.54E-18 | 3.15E-16 |
| 0.098822064 | 8.775384775 | 1.70E-18 | 3.46E-16 |
| 0.21418853 | 8.758970217 | 1.97E-18 | 3.99E-16 |
| 0.069974404 | 8.741441172 | 2.30E-18 | 4.63E-16 |
| 0.456020558 | 8.682056402 | 3.89E-18 | 7.78E-16 |
| 0.06713564 | 8.681487819 | 3.91E-18 | 7.79E-16 |
| 0.044819113 | 8.648529372 | 5.22E-18 | 1.03E-15 |
| 0.050437902 | 8.641690285 | 5.54E-18 | 1.09E-15 |
| 0.168380949 | 8.613262406 | 7.10E-18 | 1.39E-15 |
| 0.096829246 | 8.607752697 | 7.45E-18 | 1.46E-15 |
| 0.125810666 | 8.596247946 | 8.24E-18 | 1.60E-15 |
| 0.113623214 | 8.594667848 | 8.35E-18 | 1.62E-15 |
| 0.119791302 | 8.58316943 | 9.23E-18 | 1.78E-15 |
| 0.064165453 | 8.571895527 | 1.02E-17 | 1.95E-15 |
| 0.372515695 | 8.564474993 | 1.09E-17 | 2.07E-15 |
| 0.119182477 | 8.55793893 | 1.15E-17 | 2.18E-15 |
| 0.124724252 | 8.538399189 | 1.36E-17 | 2.57E-15 |
| 0.080088644 | -8.517804086 | 1.63E-17 | 3.06E-15 |
| 0.1395301 | 8.51492484 | 1.67E-17 | 3.12E-15 |
| 0.155996234 | 8.484091447 | 2.17E-17 | 4.05E-15 |
| 1.120382421 | -8.483205506 | 2.19E-17 | 4.07E-15 |
| 0.211418957 | 8.482351983 | 2.21E-17 | 4.08E-15 |
| 0.189219733 | 8.456790714 | 2.75E-17 | 5.06E-15 |
| 0.182597947 | 8.453476089 | 2.83E-17 | 5.18E-15 |
| 0.150041529 | -8.441195391 | 3.14E-17 | 5.73E-15 |
| 0.205336107 | -8.428952701 | 3.49E-17 | 6.33E-15 |

| | | | |
|---|---|---|---|
| 0.472520715 | 8.407978885 | 4.17E-17 | 7.54E-15 |
| 0.162664938 | 8.400356633 | 4.45E-17 | 8.01E-15 |
| 1.158017791 | 8.398700286 | 4.51E-17 | 8.09E-15 |
| 0.272949448 | 8.354772176 | 6.56E-17 | 1.17E-14 |
| 0.076465492 | -8.326235554 | 8.35E-17 | 1.48E-14 |
| 0.103734839 | -8.319967966 | 8.80E-17 | 1.56E-14 |
| 0.454752671 | 8.309125515 | 9.64E-17 | 1.70E-14 |
| 0.315456773 | -8.303621326 | 1.01E-16 | 1.77E-14 |
| 0.38022848 | 8.279320902 | 1.24E-16 | 2.15E-14 |
| 0.075837099 | 8.279235523 | 1.24E-16 | 2.15E-14 |
| 0.118889718 | 8.277483306 | 1.26E-16 | 2.18E-14 |
| 0.10097623 | 8.273384248 | 1.30E-16 | 2.24E-14 |
| 0.112401941 | -8.262334306 | 1.43E-16 | 2.45E-14 |
| 0.114709083 | 8.228662786 | 1.89E-16 | 3.23E-14 |
| 0.111610832 | 8.225197488 | 1.95E-16 | 3.32E-14 |
| 0.100591991 | 8.216386812 | 2.10E-16 | 3.55E-14 |
| 0.09180829 | -8.214449524 | 2.13E-16 | 3.60E-14 |
| 0.246713574 | -8.213078652 | 2.16E-16 | 3.62E-14 |
| 0.07200948 | 8.210782692 | 2.20E-16 | 3.68E-14 |
| 0.101438776 | 8.204593 | 2.31E-16 | 3.86E-14 |
| 0.303068113 | 8.171274584 | 3.05E-16 | 5.06E-14 |
| 0.089757515 | -8.160448595 | 3.34E-16 | 5.52E-14 |
| 0.153908347 | 8.154057685 | 3.52E-16 | 5.79E-14 |
| 0.231329998 | 8.137666137 | 4.03E-16 | 6.61E-14 |
| 1.055057328 | -8.133207789 | 4.18E-16 | 6.83E-14 |
| 0.071305705 | 8.111863074 | 4.98E-16 | 8.11E-14 |
| 0.117828605 | 8.110722329 | 5.03E-16 | 8.15E-14 |
| 1.089631439 | 8.109441579 | 5.09E-16 | 8.20E-14 |
| 1.113456083 | 8.107329342 | 5.17E-16 | 8.32E-14 |
| 0.144828094 | -8.092790845 | 5.83E-16 | 9.33E-14 |
| 0.356763821 | 8.083863441 | 6.27E-16 | 1.00E-13 |
| 0.0966987 | 8.08249207 | 6.35E-16 | 1.01E-13 |
| 0.105475604 | 8.081197037 | 6.41E-16 | 1.01E-13 |
| 1.171570345 | -8.073642337 | 6.82E-16 | 1.08E-13 |
| 0.429860422 | 8.040620422 | 8.94E-16 | 1.40E-13 |
| 0.161889625 | -8.040237326 | 8.97E-16 | 1.40E-13 |
| 0.133240881 | 8.02438564 | 1.02E-15 | 1.59E-13 |
| 1.136469082 | 8.020578246 | 1.05E-15 | 1.63E-13 |
| 0.489802998 | 8.020414511 | 1.05E-15 | 1.63E-13 |
| 0.357657992 | 8.013659742 | 1.11E-15 | 1.71E-13 |
| 0.183088031 | 8.006505005 | 1.18E-15 | 1.81E-13 |
| 0.125459931 | -7.986420216 | 1.39E-15 | 2.12E-13 |
| 0.747391994 | 7.980644391 | 1.46E-15 | 2.22E-13 |
| 0.058616251 | 7.96092207 | 1.71E-15 | 2.59E-13 |
| 0.143966643 | 7.946865035 | 1.91E-15 | 2.89E-13 |

| | | | |
| --- | --- | --- | --- |
| 1.088790599 | 7.940010138 | 2.02E-15 | 3.04E-13 |
| 0.96700415 | 7.936755426 | 2.08E-15 | 3.11E-13 |
| 0.112220069 | 7.932121055 | 2.15E-15 | 3.22E-13 |
| 0.390911618 | 7.930007027 | 2.19E-15 | 3.26E-13 |
| 0.057925151 | 7.923798021 | 2.30E-15 | 3.42E-13 |
| 0.382885688 | 7.916374101 | 2.45E-15 | 3.62E-13 |
| 0.524574562 | 7.908934567 | 2.60E-15 | 3.82E-13 |
| 1.138145734 | 7.904902057 | 2.68E-15 | 3.94E-13 |
| 0.106015768 | 7.901146243 | 2.76E-15 | 4.04E-13 |
| 0.191293831 | 7.892272347 | 2.97E-15 | 4.32E-13 |
| 0.0477748 | 7.890408361 | 3.01E-15 | 4.37E-13 |
| 0.162057148 | 7.87387056 | 3.44E-15 | 4.97E-13 |
| 0.075507908 | -7.851996153 | 4.09E-15 | 5.89E-13 |
| 0.070702183 | 7.851901263 | 4.10E-15 | 5.89E-13 |
| 1.135620609 | -7.849483346 | 4.18E-15 | 5.98E-13 |
| 0.144706914 | 7.845282301 | 4.32E-15 | 6.16E-13 |
| 0.044913852 | 7.838095241 | 4.57E-15 | 6.50E-13 |
| 1.184060273 | 7.836953473 | 4.62E-15 | 6.54E-13 |
| 0.221059668 | -7.816458798 | 5.43E-15 | 7.67E-13 |
| 0.202763628 | 7.80649033 | 5.88E-15 | 8.27E-13 |
| 0.531844453 | 7.805184776 | 5.94E-15 | 8.33E-13 |
| 1.21069335 | -7.804040201 | 6.00E-15 | 8.38E-13 |
| 1.273051449 | 7.802801619 | 6.05E-15 | 8.43E-13 |
| 0.089183034 | 7.802135273 | 6.09E-15 | 8.45E-13 |
| 0.05795114 | -7.780983258 | 7.20E-15 | 9.95E-13 |
| 1.29067165 | 7.771567179 | 7.75E-15 | 1.07E-12 |
| 0.300795184 | 7.752889623 | 8.98E-15 | 1.23E-12 |
| 0.11069683 | -7.742131576 | 9.78E-15 | 1.34E-12 |
| 0.168726785 | 7.741127687 | 9.85E-15 | 1.34E-12 |
| 1.081573919 | 7.728244542 | 1.09E-14 | 1.48E-12 |
| 0.070644155 | -7.659362928 | 1.87E-14 | 2.53E-12 |
| 0.180266913 | 7.63918663 | 2.19E-14 | 2.95E-12 |
| 1.116210245 | 7.635655194 | 2.25E-14 | 3.02E-12 |
| 0.231852578 | 7.63434704 | 2.27E-14 | 3.05E-12 |
| 1.166587248 | 7.632992239 | 2.29E-14 | 3.07E-12 |
| 0.176597176 | 7.632666731 | 2.30E-14 | 3.07E-12 |
| 0.150959228 | -7.629406332 | 2.36E-14 | 3.13E-12 |
| 0.130626029 | -7.624648688 | 2.45E-14 | 3.24E-12 |
| 0.993595572 | 7.620167838 | 2.53E-14 | 3.34E-12 |
| 0.075047086 | 7.617918534 | 2.58E-14 | 3.39E-12 |
| 0.089080884 | -7.614484907 | 2.65E-14 | 3.47E-12 |
| 0.102992602 | -7.604418649 | 2.86E-14 | 3.74E-12 |
| 0.082781682 | -7.598031672 | 3.01E-14 | 3.92E-12 |
| 0.254774153 | 7.597180491 | 3.03E-14 | 3.93E-12 |
| 0.419715684 | 7.590509457 | 3.19E-14 | 4.13E-12 |

| | | | |
|---|---|---|---|
| 0.127891082 | -7.584908656 | 3.33E-14 | 4.29E-12 |
| 0.141220077 | 7.582840473 | 3.38E-14 | 4.35E-12 |
| 0.101188056 | 7.58225426 | 3.40E-14 | 4.36E-12 |
| 0.077099347 | 7.578638392 | 3.49E-14 | 4.46E-12 |
| 0.060980811 | 7.569322361 | 3.75E-14 | 4.78E-12 |
| 1.246365373 | -7.568022427 | 3.79E-14 | 4.81E-12 |
| 0.079160834 | -7.567634008 | 3.80E-14 | 4.81E-12 |
| 0.639961431 | 7.562163702 | 3.96E-14 | 5.01E-12 |
| 0.202666786 | 7.534604399 | 4.90E-14 | 6.17E-12 |
| 1.152914007 | 7.526643233 | 5.21E-14 | 6.51E-12 |
| 0.090992736 | 7.526625236 | 5.21E-14 | 6.51E-12 |
| 3.185761721 | 7.511464132 | 5.85E-14 | 7.29E-12 |
| 0.508823715 | 7.507107617 | 6.04E-14 | 7.52E-12 |
| 0.128211017 | 7.505183857 | 6.13E-14 | 7.60E-12 |
| 0.31187459 | 7.504227784 | 6.18E-14 | 7.64E-12 |
| 0.128669972 | 7.503672674 | 6.21E-14 | 7.65E-12 |
| 1.148376168 | 7.489165496 | 6.93E-14 | 8.51E-12 |
| 0.152472389 | -7.488385546 | 6.97E-14 | 8.54E-12 |
| 1.148194381 | -7.486851831 | 7.05E-14 | 8.61E-12 |
| 0.2420783 | -7.479507766 | 7.46E-14 | 9.08E-12 |
| 0.066711519 | -7.471738553 | 7.91E-14 | 9.61E-12 |
| 0.204907578 | 7.466419345 | 8.24E-14 | 9.97E-12 |
| 1.12395872 | -7.444805953 | 9.71E-14 | 1.17E-11 |
| 0.231839239 | 7.443078669 | 9.84E-14 | 1.18E-11 |
| 0.131633733 | 7.433671782 | 1.06E-13 | 1.27E-11 |
| 1.139157598 | 7.420204013 | 1.17E-13 | 1.40E-11 |
| 0.093895238 | 7.407254647 | 1.29E-13 | 1.54E-11 |
| 1.079655013 | -7.406316697 | 1.30E-13 | 1.54E-11 |
| 0.211109701 | 7.403933845 | 1.32E-13 | 1.57E-11 |
| 0.470225725 | 7.386336348 | 1.51E-13 | 1.78E-11 |
| 0.052832508 | 7.376303012 | 1.63E-13 | 1.92E-11 |
| 0.317173334 | 7.364459908 | 1.78E-13 | 2.09E-11 |
| 0.076611874 | -7.352200668 | 1.95E-13 | 2.28E-11 |
| 0.060666778 | 7.333459059 | 2.24E-13 | 2.62E-11 |
| 0.465486302 | 7.33327658 | 2.25E-13 | 2.62E-11 |
| 0.137606265 | 7.330206031 | 2.30E-13 | 2.67E-11 |
| 1.108297679 | 7.32706223 | 2.35E-13 | 2.73E-11 |
| 0.108604741 | -7.322593496 | 2.43E-13 | 2.81E-11 |
| 0.277824127 | 7.32117954 | 2.46E-13 | 2.83E-11 |
| 0.102737123 | 7.319985548 | 2.48E-13 | 2.85E-11 |
| 0.08158928 | -7.312210269 | 2.63E-13 | 3.01E-11 |
| 0.103111345 | 7.305962318 | 2.75E-13 | 3.14E-11 |
| 0.099913 | -7.305920626 | 2.75E-13 | 3.14E-11 |
| 0.159499944 | 7.304930586 | 2.77E-13 | 3.15E-11 |
| 3.280608002 | 7.296792203 | 2.95E-13 | 3.34E-11 |

| | | | |
|---|---|---|---|
| 0.101557959 | 7.278640354 | 3.37E-13 | 3.81E-11 |
| 0.452643298 | 7.277093877 | 3.41E-13 | 3.84E-11 |
| 3.383688535 | 7.272288647 | 3.53E-13 | 3.97E-11 |
| 3.383690724 | 7.26951078 | 3.61E-13 | 4.04E-11 |
| 0.086855294 | -7.260191956 | 3.87E-13 | 4.32E-11 |
| 3.383549387 | 7.258159148 | 3.92E-13 | 4.36E-11 |
| 3.383549387 | 7.258159148 | 3.92E-13 | 4.36E-11 |
| 1.306354283 | 7.238088218 | 4.55E-13 | 5.04E-11 |
| 0.068072726 | 7.235138772 | 4.65E-13 | 5.14E-11 |
| 0.121507468 | -7.227816773 | 4.91E-13 | 5.41E-11 |
| 0.255614606 | 7.222438771 | 5.11E-13 | 5.60E-11 |
| 0.255614606 | 7.222438771 | 5.11E-13 | 5.60E-11 |
| 0.131523937 | 7.215227665 | 5.38E-13 | 5.88E-11 |
| 0.107185904 | -7.21113968 | 5.55E-13 | 6.05E-11 |
| 0.17247356 | 7.199902051 | 6.03E-13 | 6.54E-11 |
| 0.14015936 | 7.199759351 | 6.03E-13 | 6.54E-11 |
| 0.12216991 | 7.194272325 | 6.28E-13 | 6.79E-11 |
| 0.110493877 | -7.179801121 | 6.98E-13 | 7.53E-11 |
| 0.138356899 | -7.174557895 | 7.25E-13 | 7.80E-11 |
| 0.068889465 | 7.170224467 | 7.49E-13 | 8.03E-11 |
| 0.06068546 | 7.165737139 | 7.74E-13 | 8.27E-11 |
| 3.302612221 | 7.165508228 | 7.75E-13 | 8.27E-11 |
| 0.053439095 | 7.162566498 | 7.92E-13 | 8.43E-11 |
| 0.190410973 | 7.161906616 | 7.96E-13 | 8.45E-11 |
| 0.064822568 | -7.140085247 | 9.33E-13 | 9.88E-11 |
| 0.907065239 | 7.133180019 | 9.81E-13 | 1.04E-10 |
| 0.077854618 | 7.130792913 | 9.98E-13 | 1.05E-10 |
| 0.111605777 | -7.126628108 | 1.03E-12 | 1.08E-10 |
| 3.265156959 | -7.125366344 | 1.04E-12 | 1.09E-10 |
| 1.361323306 | 7.108129778 | 1.18E-12 | 1.23E-10 |
| 0.10913527 | 7.106498319 | 1.19E-12 | 1.24E-10 |
| 1.290758979 | 7.105842615 | 1.20E-12 | 1.24E-10 |
| 0.052896344 | -7.098918699 | 1.26E-12 | 1.30E-10 |
| 1.355800475 | -7.09514315 | 1.29E-12 | 1.34E-10 |
| 0.209963125 | 7.089402953 | 1.35E-12 | 1.39E-10 |
| 0.085389961 | 7.088942719 | 1.35E-12 | 1.39E-10 |
| 0.11101442 | 7.088499549 | 1.36E-12 | 1.39E-10 |
| 0.129876813 | 7.087697519 | 1.36E-12 | 1.40E-10 |
| 0.243113125 | -7.073746979 | 1.51E-12 | 1.54E-10 |
| 0.112004959 | 7.07316793 | 1.51E-12 | 1.54E-10 |
| 0.13976931 | 7.070016549 | 1.55E-12 | 1.57E-10 |
| 1.206683632 | 7.062743154 | 1.63E-12 | 1.66E-10 |
| 0.089056918 | -7.038867546 | 1.94E-12 | 1.96E-10 |
| 0.147067837 | 7.03819949 | 1.95E-12 | 1.96E-10 |
| 0.310852827 | 7.036499224 | 1.97E-12 | 1.98E-10 |

| | | | |
|---|---|---|---|
| 0.17738025 | -7.033195525 | 2.02E-12 | 2.03E-10 |
| 3.281063349 | -7.023556552 | 2.16E-12 | 2.17E-10 |
| 0.099346515 | 7.019793158 | 2.22E-12 | 2.22E-10 |
| 1.285851246 | 7.006380897 | 2.45E-12 | 2.44E-10 |
| 0.085420838 | 7.00364099 | 2.49E-12 | 2.48E-10 |
| 0.291356906 | 6.996457374 | 2.63E-12 | 2.60E-10 |
| 0.177734354 | -6.993936321 | 2.67E-12 | 2.64E-10 |
| 0.188148751 | 6.990756529 | 2.73E-12 | 2.70E-10 |
| 0.087094401 | -6.982989536 | 2.89E-12 | 2.84E-10 |
| 0.072301674 | 6.978409515 | 2.99E-12 | 2.93E-10 |
| 0.486266602 | 6.956590823 | 3.49E-12 | 3.42E-10 |
| 0.168501169 | 6.953485173 | 3.56E-12 | 3.48E-10 |
| 0.22306063 | 6.931187202 | 4.17E-12 | 4.07E-10 |
| 3.383764346 | -6.929775418 | 4.22E-12 | 4.10E-10 |
| 0.197135296 | 6.92823454 | 4.26E-12 | 4.13E-10 |
| 0.083682926 | 6.925896986 | 4.33E-12 | 4.19E-10 |
| 0.473740861 | 6.92558612 | 4.34E-12 | 4.19E-10 |
| 0.142743793 | -6.919069584 | 4.55E-12 | 4.38E-10 |
| 0.118182551 | -6.912121325 | 4.77E-12 | 4.59E-10 |
| 0.070883095 | 6.88489557 | 5.78E-12 | 5.55E-10 |
| 1.304849692 | 6.864549079 | 6.67E-12 | 6.38E-10 |
| 1.108909565 | -6.861541833 | 6.81E-12 | 6.50E-10 |
| 1.228146801 | 6.859387009 | 6.92E-12 | 6.58E-10 |
| 0.061975909 | 6.859171788 | 6.93E-12 | 6.58E-10 |
| 0.274650189 | 6.821676454 | 9.00E-12 | 8.53E-10 |
| 0.086119443 | 6.818698377 | 9.19E-12 | 8.69E-10 |
| 0.342581312 | 6.818348064 | 9.21E-12 | 8.69E-10 |
| 0.167319314 | 6.81512781 | 9.42E-12 | 8.86E-10 |
| 0.097752312 | 6.813244655 | 9.54E-12 | 8.96E-10 |
| 0.141351566 | 6.810640634 | 9.72E-12 | 9.10E-10 |
| 0.122272767 | -6.807098187 | 9.96E-12 | 9.31E-10 |
| 0.384243541 | 6.792688405 | 1.10E-11 | 1.03E-09 |
| 0.587555648 | 6.786851161 | 1.15E-11 | 1.07E-09 |
| 0.112928774 | 6.786200105 | 1.15E-11 | 1.07E-09 |
| 0.103250372 | -6.784208812 | 1.17E-11 | 1.08E-09 |
| 1.36828161 | 6.779347993 | 1.21E-11 | 1.12E-09 |
| 1.208698283 | 6.777122473 | 1.23E-11 | 1.13E-09 |
| 0.126460239 | -6.774711503 | 1.25E-11 | 1.15E-09 |
| 0.056287711 | 6.773243851 | 1.26E-11 | 1.16E-09 |
| 0.135766342 | 6.759409538 | 1.39E-11 | 1.27E-09 |
| 0.089316861 | 6.753867945 | 1.44E-11 | 1.32E-09 |
| 0.05543577 | 6.750098538 | 1.48E-11 | 1.35E-09 |
| 0.185140815 | 6.746188887 | 1.52E-11 | 1.38E-09 |
| 0.313237946 | 6.745416491 | 1.53E-11 | 1.38E-09 |
| 0.546032124 | 6.741611455 | 1.57E-11 | 1.42E-09 |

| | | | |
|---|---|---|---|
| 1.210842341 | -6.727997268 | 1.72E-11 | 1.55E-09 |
| 0.149820283 | 6.710844148 | 1.94E-11 | 1.74E-09 |
| 0.065162057 | 6.708428264 | 1.97E-11 | 1.77E-09 |
| 0.519080928 | 6.698762711 | 2.10E-11 | 1.89E-09 |
| 0.253603118 | 6.696140139 | 2.14E-11 | 1.92E-09 |
| 0.086891916 | 6.69227344 | 2.20E-11 | 1.96E-09 |
| 0.03777697 | 6.689046275 | 2.25E-11 | 2.00E-09 |
| 0.377529919 | -6.684358524 | 2.32E-11 | 2.06E-09 |
| 0.460453615 | 6.670195913 | 2.55E-11 | 2.27E-09 |
| 1.290981938 | -6.669214349 | 2.57E-11 | 2.28E-09 |
| 0.453169028 | 6.640390787 | 3.13E-11 | 2.77E-09 |
| 0.3938087 | 6.63598399 | 3.22E-11 | 2.84E-09 |
| 0.092847351 | -6.634604585 | 3.25E-11 | 2.86E-09 |
| 1.17631744 | 6.628559493 | 3.39E-11 | 2.98E-09 |
| 0.0908023 | 6.627752659 | 3.41E-11 | 2.99E-09 |
| 1.311439798 | -6.609030163 | 3.87E-11 | 3.38E-09 |
| 0.194031252 | 6.606790482 | 3.93E-11 | 3.43E-09 |
| 1.092992466 | 6.603588352 | 4.01E-11 | 3.49E-09 |
| 0.072187704 | 6.597611984 | 4.18E-11 | 3.63E-09 |
| 0.219435963 | -6.594344427 | 4.27E-11 | 3.70E-09 |
| 0.122367552 | 6.592533413 | 4.32E-11 | 3.74E-09 |
| 1.295317146 | 6.586561971 | 4.50E-11 | 3.89E-09 |
| 0.146896806 | 6.584427947 | 4.57E-11 | 3.93E-09 |
| 0.135843191 | 6.546455341 | 5.89E-11 | 5.06E-09 |
| 0.117850765 | 6.546293724 | 5.90E-11 | 5.06E-09 |
| 0.081172293 | 6.543796233 | 6.00E-11 | 5.13E-09 |
| 0.155087233 | 6.542897579 | 6.03E-11 | 5.15E-09 |
| 0.595544584 | 6.53841832 | 6.22E-11 | 5.30E-09 |
| 0.061455978 | -6.527644397 | 6.68E-11 | 5.68E-09 |
| 0.316897354 | 6.524981156 | 6.80E-11 | 5.77E-09 |
| 1.234491008 | -6.524288082 | 6.83E-11 | 5.79E-09 |
| 1.330923934 | 6.519631926 | 7.05E-11 | 5.96E-09 |
| 0.09690445 | 6.51775058 | 7.14E-11 | 6.02E-09 |
| 0.227460182 | 6.515126582 | 7.26E-11 | 6.11E-09 |
| 0.096605469 | 6.513564486 | 7.34E-11 | 6.16E-09 |
| 0.161101691 | 6.512787911 | 7.38E-11 | 6.18E-09 |
| 0.169945532 | -6.510624594 | 7.48E-11 | 6.26E-09 |
| 0.193891562 | -6.508801817 | 7.58E-11 | 6.32E-09 |
| 0.058629108 | 6.499361372 | 8.07E-11 | 6.72E-09 |
| 0.964777562 | 6.495705591 | 8.26E-11 | 6.87E-09 |
| 0.052328347 | -6.491425939 | 8.50E-11 | 7.06E-09 |
| 1.169330437 | 6.482239266 | 9.04E-11 | 7.47E-09 |
| 0.147783053 | -6.482234577 | 9.04E-11 | 7.47E-09 |
| 1.209727764 | 6.478902108 | 9.24E-11 | 7.62E-09 |
| 0.232323729 | 6.474050732 | 9.54E-11 | 7.85E-09 |

| | | | |
|---|---|---|---|
| 0.255676489 | -6.463700158 | 1.02E-10 | 8.39E-09 |
| 0.164101151 | -6.460132265 | 1.05E-10 | 8.56E-09 |
| 0.118509056 | 6.460063076 | 1.05E-10 | 8.56E-09 |
| 0.165703136 | 6.458492194 | 1.06E-10 | 8.63E-09 |
| 0.987912173 | 6.456769745 | 1.07E-10 | 8.72E-09 |
| 0.120759267 | 6.456337003 | 1.07E-10 | 8.72E-09 |
| 0.429442354 | 6.441386344 | 1.18E-10 | 9.61E-09 |
| 0.110150275 | 6.438620425 | 1.21E-10 | 9.76E-09 |
| 0.408232768 | 6.437790517 | 1.21E-10 | 9.80E-09 |
| 1.356581396 | 6.436013274 | 1.23E-10 | 9.89E-09 |
| 0.141015868 | -6.430662811 | 1.27E-10 | 1.02E-08 |
| 0.078241657 | 6.430006966 | 1.28E-10 | 1.03E-08 |
| 0.208576711 | 6.425488167 | 1.31E-10 | 1.05E-08 |
| 0.086602633 | -6.416849556 | 1.39E-10 | 1.11E-08 |
| 0.110368977 | -6.413525546 | 1.42E-10 | 1.14E-08 |
| 0.154236269 | 6.410213787 | 1.45E-10 | 1.16E-08 |
| 0.110456592 | 6.407299036 | 1.48E-10 | 1.18E-08 |
| 0.067436849 | 6.406540723 | 1.49E-10 | 1.18E-08 |
| 0.108658219 | 6.405542983 | 1.50E-10 | 1.19E-08 |
| 0.116916622 | 6.404918186 | 1.50E-10 | 1.19E-08 |
| 0.16974151 | -6.404101768 | 1.51E-10 | 1.19E-08 |
| 0.360487258 | -6.401379577 | 1.54E-10 | 1.21E-08 |
| 0.123427677 | -6.397317939 | 1.58E-10 | 1.24E-08 |
| 0.071356941 | -6.392866261 | 1.63E-10 | 1.28E-08 |
| 1.248453573 | 6.390625551 | 1.65E-10 | 1.29E-08 |
| 0.228444304 | 6.389641934 | 1.66E-10 | 1.30E-08 |
| 0.088852647 | 6.387878107 | 1.68E-10 | 1.31E-08 |
| 1.151224275 | 6.377518399 | 1.80E-10 | 1.40E-08 |
| 0.268512915 | 6.375402967 | 1.82E-10 | 1.42E-08 |
| 0.431747288 | 6.360314121 | 2.01E-10 | 1.56E-08 |
| 1.143930451 | 6.353127248 | 2.11E-10 | 1.63E-08 |
| 0.160215012 | -6.347580849 | 2.19E-10 | 1.69E-08 |
| 0.175545828 | 6.346274479 | 2.21E-10 | 1.70E-08 |
| 0.075853679 | -6.332932176 | 2.41E-10 | 1.85E-08 |
| 0.096650703 | 6.332640164 | 2.41E-10 | 1.85E-08 |
| 0.340745926 | 6.331804199 | 2.42E-10 | 1.86E-08 |
| 0.241253299 | 6.326148512 | 2.51E-10 | 1.92E-08 |
| 1.431013777 | 6.32331936 | 2.56E-10 | 1.96E-08 |
| 0.188511189 | 6.321580652 | 2.59E-10 | 1.97E-08 |
| 0.423883484 | -6.313019101 | 2.74E-10 | 2.08E-08 |
| 0.244176596 | -6.312922129 | 2.74E-10 | 2.08E-08 |
| 0.060892068 | 6.309170434 | 2.81E-10 | 2.13E-08 |
| 0.096477338 | 6.307123983 | 2.84E-10 | 2.15E-08 |
| 0.101572059 | 6.282532459 | 3.33E-10 | 2.52E-08 |
| 0.071709375 | 6.279551758 | 3.40E-10 | 2.56E-08 |

| | | | |
|---|---|---|---|
| 0.16647406 | -6.277369859 | 3.44E-10 | 2.59E-08 |
| 0.174821439 | -6.267803292 | 3.66E-10 | 2.75E-08 |
| 0.077945107 | -6.254946397 | 3.98E-10 | 2.98E-08 |
| 0.12982851 | 6.244836361 | 4.24E-10 | 3.18E-08 |
| 1.229833417 | 6.244291716 | 4.26E-10 | 3.18E-08 |
| 0.179971772 | -6.24092921 | 4.35E-10 | 3.25E-08 |
| 1.226834613 | -6.239947867 | 4.38E-10 | 3.26E-08 |
| 0.613320058 | 6.238764054 | 4.41E-10 | 3.28E-08 |
| 0.166466551 | -6.234235047 | 4.54E-10 | 3.37E-08 |
| 0.069564059 | 6.229543465 | 4.68E-10 | 3.46E-08 |
| 0.705685753 | 6.224241923 | 4.84E-10 | 3.58E-08 |
| 0.151203579 | -6.2211865 | 4.93E-10 | 3.64E-08 |
| 0.459285975 | 6.218801213 | 5.01E-10 | 3.69E-08 |
| 0.127357689 | -6.21422973 | 5.16E-10 | 3.79E-08 |
| 0.18460764 | 6.21366709 | 5.18E-10 | 3.79E-08 |
| 0.11953803 | -6.21358238 | 5.18E-10 | 3.79E-08 |
| 0.190862956 | 6.212762595 | 5.21E-10 | 3.81E-08 |
| 0.352677995 | 6.204241946 | 5.50E-10 | 4.01E-08 |
| 0.936865201 | 6.202934478 | 5.54E-10 | 4.04E-08 |
| 0.086346518 | 6.202015064 | 5.57E-10 | 4.05E-08 |
| 0.214282564 | 6.200066175 | 5.64E-10 | 4.10E-08 |
| 0.250844052 | 6.198307194 | 5.71E-10 | 4.14E-08 |
| 1.222995826 | -6.196917939 | 5.76E-10 | 4.17E-08 |
| 0.130278786 | 6.194805438 | 5.84E-10 | 4.21E-08 |
| 0.205652602 | 6.19211819 | 5.94E-10 | 4.28E-08 |
| 0.410878091 | 6.191705065 | 5.95E-10 | 4.28E-08 |
| 0.103858346 | 6.191089226 | 5.97E-10 | 4.29E-08 |
| 0.082734915 | -6.179654546 | 6.42E-10 | 4.61E-08 |
| 0.119350262 | -6.178976649 | 6.45E-10 | 4.62E-08 |
| 0.141630015 | -6.172878537 | 6.71E-10 | 4.79E-08 |
| 0.095718901 | 6.171539167 | 6.76E-10 | 4.82E-08 |
| 0.134336014 | -6.167508386 | 6.94E-10 | 4.94E-08 |
| 0.097250373 | -6.16634349 | 6.99E-10 | 4.97E-08 |
| 0.54956721 | 6.159846918 | 7.28E-10 | 5.15E-08 |
| 0.087898974 | 6.159792769 | 7.28E-10 | 5.15E-08 |
| 0.128260821 | 6.159746518 | 7.29E-10 | 5.15E-08 |
| 0.130462171 | 6.159437404 | 7.30E-10 | 5.15E-08 |
| 0.1111007 | 6.157198578 | 7.40E-10 | 5.21E-08 |
| 0.491277357 | 6.156785182 | 7.42E-10 | 5.21E-08 |
| 0.147743982 | -6.15678178 | 7.42E-10 | 5.21E-08 |
| 0.309488303 | 6.156362096 | 7.44E-10 | 5.22E-08 |
| 0.105895244 | -6.13949894 | 8.28E-10 | 5.79E-08 |
| 0.463090245 | 6.136609873 | 8.43E-10 | 5.89E-08 |
| 0.08483642 | -6.126339991 | 8.99E-10 | 6.27E-08 |
| 0.217671233 | 6.125342872 | 9.05E-10 | 6.30E-08 |

| | | | |
|---|---|---|---|
| 0.121170402 | 6.12322772 | 9.17E-10 | 6.37E-08 |
| 0.177704406 | 6.121214334 | 9.29E-10 | 6.43E-08 |
| 0.111651271 | 6.121181154 | 9.29E-10 | 6.43E-08 |
| 0.240291629 | 6.120356859 | 9.34E-10 | 6.46E-08 |
| 0.122673582 | 6.119512551 | 9.39E-10 | 6.48E-08 |
| 0.044967971 | 6.110098338 | 9.96E-10 | 6.86E-08 |
| 0.069494272 | 6.101256179 | 1.05E-09 | 7.24E-08 |
| 0.09595856 | -6.09457625 | 1.10E-09 | 7.54E-08 |
| 0.372835357 | 6.091756612 | 1.12E-09 | 7.66E-08 |
| 0.189473546 | -6.090148495 | 1.13E-09 | 7.72E-08 |
| 1.403160459 | 6.089019073 | 1.14E-09 | 7.74E-08 |
| 1.403160459 | 6.089019073 | 1.14E-09 | 7.74E-08 |
| 1.403160459 | 6.089019073 | 1.14E-09 | 7.74E-08 |
| 0.11984909 | -6.085628355 | 1.16E-09 | 7.89E-08 |
| 0.16605596 | -6.082058489 | 1.19E-09 | 8.05E-08 |
| 0.122586551 | -6.070257075 | 1.28E-09 | 8.65E-08 |
| 0.147600779 | -6.070106036 | 1.28E-09 | 8.65E-08 |
| 0.077305765 | 6.064294584 | 1.33E-09 | 8.95E-08 |
| 0.169333631 | 6.057643295 | 1.38E-09 | 9.31E-08 |
| 0.495392781 | 6.053567345 | 1.42E-09 | 9.54E-08 |
| 0.133850766 | -6.052622811 | 1.43E-09 | 9.57E-08 |
| 0.323056974 | -6.05175335 | 1.43E-09 | 9.57E-08 |
| 0.323056974 | -6.05175335 | 1.43E-09 | 9.57E-08 |
| 0.323056974 | -6.05175335 | 1.43E-09 | 9.57E-08 |
| 0.323056974 | -6.05175335 | 1.43E-09 | 9.57E-08 |
| 0.236221787 | 6.045527481 | 1.49E-09 | 9.93E-08 |
| 0.066263004 | 6.039101369 | 1.55E-09 | 1.03E-07 |
| 0.090825737 | 6.037595542 | 1.56E-09 | 1.04E-07 |
| 0.112857586 | 6.032785591 | 1.61E-09 | 1.07E-07 |
| 0.354634153 | 6.02535816 | 1.69E-09 | 1.12E-07 |
| 0.471862689 | 6.022072659 | 1.72E-09 | 1.14E-07 |
| 0.111930853 | 6.016181122 | 1.79E-09 | 1.18E-07 |
| 0.181181615 | -6.016169058 | 1.79E-09 | 1.18E-07 |
| 0.107780353 | 6.011589582 | 1.84E-09 | 1.21E-07 |
| 0.120327306 | 6.010430993 | 1.85E-09 | 1.22E-07 |
| 0.19219939 | 6.009072055 | 1.87E-09 | 1.22E-07 |
| 0.116465947 | -6.007004535 | 1.89E-09 | 1.24E-07 |
| 0.528798038 | 6.006371986 | 1.90E-09 | 1.24E-07 |
| 0.148260013 | 6.003081266 | 1.94E-09 | 1.26E-07 |
| 0.113089967 | 5.997757472 | 2.00E-09 | 1.30E-07 |
| 1.265840271 | 5.993798497 | 2.05E-09 | 1.33E-07 |
| 0.079679015 | 5.986770809 | 2.14E-09 | 1.39E-07 |
| 0.172457769 | 5.982368843 | 2.20E-09 | 1.43E-07 |
| 0.109895275 | -5.978587943 | 2.25E-09 | 1.46E-07 |
| 0.125488356 | -5.977545304 | 2.27E-09 | 1.46E-07 |

| | | | |
|---|---|---|---|
| 0.075754797 | 5.97624182 | 2.28E-09 | 1.47E-07 |
| 0.107447903 | 5.962832723 | 2.48E-09 | 1.60E-07 |
| 0.06028443 | 5.959804689 | 2.53E-09 | 1.62E-07 |
| 0.073809148 | 5.958559129 | 2.54E-09 | 1.63E-07 |
| 0.24488362 | 5.957154722 | 2.57E-09 | 1.65E-07 |
| 0.587635301 | 5.948202262 | 2.71E-09 | 1.74E-07 |
| 0.135832406 | 5.946405592 | 2.74E-09 | 1.75E-07 |
| 0.365687381 | 5.944191926 | 2.78E-09 | 1.77E-07 |
| 0.093798637 | 5.93974982 | 2.85E-09 | 1.82E-07 |
| 0.142234939 | -5.937883975 | 2.89E-09 | 1.84E-07 |
| 0.481157212 | 5.935501108 | 2.93E-09 | 1.86E-07 |
| 0.120825419 | 5.93404623 | 2.96E-09 | 1.87E-07 |
| 0.110200824 | 5.933347212 | 2.97E-09 | 1.88E-07 |
| 0.131765195 | -5.927926006 | 3.07E-09 | 1.94E-07 |
| 0.131942859 | 5.926985694 | 3.09E-09 | 1.95E-07 |
| 0.164940859 | 5.924119374 | 3.14E-09 | 1.98E-07 |
| 1.220189525 | 5.923593834 | 3.15E-09 | 1.98E-07 |
| 0.100182198 | 5.923286084 | 3.16E-09 | 1.98E-07 |
| 0.090674271 | -5.920802018 | 3.20E-09 | 2.01E-07 |
| 0.694594867 | 5.91872291 | 3.24E-09 | 2.03E-07 |
| 0.116154964 | -5.915448784 | 3.31E-09 | 2.07E-07 |
| 0.177143221 | 5.914801352 | 3.32E-09 | 2.08E-07 |
| 0.152860294 | -5.914062969 | 3.34E-09 | 2.08E-07 |
| 0.853031759 | 5.913985559 | 3.34E-09 | 2.08E-07 |
| 0.071370424 | 5.912651451 | 3.37E-09 | 2.09E-07 |
| 0.094348157 | 5.911628686 | 3.39E-09 | 2.10E-07 |
| 0.147031988 | 5.90832877 | 3.46E-09 | 2.14E-07 |
| 0.052049748 | 5.899967021 | 3.64E-09 | 2.25E-07 |
| 0.539286852 | 5.897100206 | 3.70E-09 | 2.29E-07 |
| 0.102914487 | -5.889890118 | 3.86E-09 | 2.38E-07 |
| 0.335255165 | 5.879110099 | 4.12E-09 | 2.54E-07 |
| 0.182491886 | -5.874276943 | 4.25E-09 | 2.61E-07 |
| 0.058825489 | 5.863587352 | 4.53E-09 | 2.78E-07 |
| 0.113471511 | -5.857610356 | 4.70E-09 | 2.88E-07 |
| 0.14332908 | 5.855286096 | 4.76E-09 | 2.92E-07 |
| 0.093912139 | -5.85234753 | 4.85E-09 | 2.96E-07 |
| 0.460710565 | 5.85117046 | 4.88E-09 | 2.98E-07 |
| 0.066455446 | 5.84182781 | 5.16E-09 | 3.15E-07 |
| 0.070632795 | 5.84103759 | 5.19E-09 | 3.16E-07 |
| 0.068365833 | 5.840825803 | 5.19E-09 | 3.16E-07 |
| 0.120485743 | -5.840669542 | 5.20E-09 | 3.16E-07 |
| 0.074714182 | 5.839530551 | 5.23E-09 | 3.17E-07 |
| 0.166069485 | -5.837629062 | 5.29E-09 | 3.20E-07 |
| 0.138764496 | 5.835538115 | 5.36E-09 | 3.24E-07 |
| 0.782527442 | 5.835039738 | 5.38E-09 | 3.24E-07 |

| | | | |
|---|---|---|---|
| 0.165680371 | -5.832257506 | 5.47E-09 | 3.29E-07 |
| 0.249094713 | 5.823663973 | 5.76E-09 | 3.46E-07 |
| 0.137126218 | -5.822702205 | 5.79E-09 | 3.48E-07 |
| 0.144391158 | -5.805370413 | 6.42E-09 | 3.85E-07 |
| 0.108260681 | 5.801609472 | 6.57E-09 | 3.93E-07 |
| 0.21827752 | -5.800913662 | 6.60E-09 | 3.94E-07 |
| 0.143727199 | -5.794452094 | 6.85E-09 | 4.09E-07 |
| 0.182365792 | -5.790087212 | 7.03E-09 | 4.19E-07 |
| 0.505975112 | 5.777733184 | 7.57E-09 | 4.51E-07 |
| 0.125222262 | -5.773374565 | 7.77E-09 | 4.62E-07 |
| 1.233701375 | -5.769080427 | 7.97E-09 | 4.73E-07 |
| 0.452399774 | 5.764074673 | 8.21E-09 | 4.87E-07 |
| 0.145562764 | -5.760458695 | 8.39E-09 | 4.96E-07 |
| 0.759142578 | 5.760437659 | 8.39E-09 | 4.96E-07 |
| 0.554632683 | 5.758593782 | 8.48E-09 | 5.01E-07 |
| 0.221310524 | 5.75763949 | 8.53E-09 | 5.03E-07 |
| 1.4991828 | -5.753485181 | 8.74E-09 | 5.14E-07 |
| 0.109754488 | 5.750399807 | 8.90E-09 | 5.23E-07 |
| 1.193137063 | 5.747422342 | 9.06E-09 | 5.32E-07 |
| 0.648692819 | 5.74509553 | 9.19E-09 | 5.38E-07 |
| 0.131257941 | 5.740493681 | 9.44E-09 | 5.52E-07 |
| 0.088757155 | -5.736946547 | 9.64E-09 | 5.62E-07 |
| 0.089624582 | -5.736907167 | 9.64E-09 | 5.62E-07 |
| 0.278091916 | 5.735022142 | 9.75E-09 | 5.68E-07 |
| 0.075957687 | 5.731867397 | 9.93E-09 | 5.78E-07 |
| 0.212483313 | 5.730334578 | 1.00E-08 | 5.82E-07 |
| 0.048820204 | 5.727432837 | 1.02E-08 | 5.91E-07 |
| 0.123209163 | 5.725219973 | 1.03E-08 | 5.98E-07 |
| 0.222486664 | -5.724916081 | 1.03E-08 | 5.99E-07 |
| 0.106267178 | 5.724590014 | 1.04E-08 | 5.99E-07 |
| 0.215369912 | -5.719956156 | 1.07E-08 | 6.14E-07 |
| 0.109759686 | -5.719390059 | 1.07E-08 | 6.16E-07 |
| 0.599675565 | 5.713762795 | 1.11E-08 | 6.35E-07 |
| 1.30739565 | 5.712247914 | 1.11E-08 | 6.40E-07 |
| 0.121182992 | 5.711791953 | 1.12E-08 | 6.41E-07 |
| 1.344441708 | 5.709330522 | 1.13E-08 | 6.50E-07 |
| 0.105658837 | 5.705239648 | 1.16E-08 | 6.64E-07 |
| 0.073492688 | 5.7009468 | 1.19E-08 | 6.80E-07 |
| 0.163038413 | 5.697080606 | 1.22E-08 | 6.95E-07 |
| 0.483811022 | 5.696559774 | 1.22E-08 | 6.96E-07 |
| 0.118888739 | -5.692112804 | 1.25E-08 | 7.14E-07 |
| 0.377069613 | 5.68357386 | 1.32E-08 | 7.49E-07 |
| 0.335991977 | 5.680341072 | 1.34E-08 | 7.62E-07 |
| 0.763912089 | 5.679609038 | 1.35E-08 | 7.64E-07 |
| 0.385568113 | 5.665807825 | 1.46E-08 | 8.27E-07 |

| | | | |
|---|---|---|---|
| 1.303274574 | 5.662612106 | 1.49E-08 | 8.42E-07 |
| 0.147704515 | -5.647203233 | 1.63E-08 | 9.20E-07 |
| 0.215056452 | -5.645481691 | 1.65E-08 | 9.28E-07 |
| 0.102293781 | 5.644116896 | 1.66E-08 | 9.34E-07 |
| 0.193300043 | 5.643795538 | 1.66E-08 | 9.34E-07 |
| 0.033296664 | 5.641118792 | 1.69E-08 | 9.47E-07 |
| 0.264929733 | 5.639122253 | 1.71E-08 | 9.57E-07 |
| 0.229159431 | 5.632512493 | 1.78E-08 | 9.93E-07 |
| 0.455111222 | 5.631716332 | 1.78E-08 | 9.96E-07 |
| 0.07536636 | 5.630677396 | 1.80E-08 | 1.00E-06 |
| 0.10024812 | 5.620517797 | 1.90E-08 | 1.06E-06 |
| 0.151425453 | 5.615765839 | 1.96E-08 | 1.09E-06 |
| 0.092026709 | -5.614042134 | 1.98E-08 | 1.10E-06 |
| 0.126270195 | 5.612902518 | 1.99E-08 | 1.10E-06 |
| 0.34758468 | 5.606845228 | 2.06E-08 | 1.14E-06 |
| 0.138785735 | 5.606807232 | 2.06E-08 | 1.14E-06 |
| 0.14257882 | -5.594895534 | 2.21E-08 | 1.22E-06 |
| 0.091983262 | -5.590944979 | 2.26E-08 | 1.25E-06 |
| 0.248970865 | 5.587946232 | 2.30E-08 | 1.27E-06 |
| 0.155817026 | 5.583455737 | 2.36E-08 | 1.30E-06 |
| 0.211440189 | 5.582099716 | 2.38E-08 | 1.31E-06 |
| 0.236100119 | -5.579235952 | 2.42E-08 | 1.33E-06 |
| 0.11362501 | -5.5769373 | 2.45E-08 | 1.34E-06 |
| 0.350021933 | 5.575742304 | 2.46E-08 | 1.35E-06 |
| 0.101176504 | -5.575497581 | 2.47E-08 | 1.35E-06 |
| 0.089550193 | -5.573700979 | 2.49E-08 | 1.36E-06 |
| 0.120673448 | -5.57080125 | 2.54E-08 | 1.38E-06 |
| 0.078603133 | -5.57059495 | 2.54E-08 | 1.38E-06 |
| 0.996516598 | 5.570323829 | 2.54E-08 | 1.38E-06 |
| 0.158200223 | 5.56965657 | 2.55E-08 | 1.39E-06 |
| 0.127132124 | -5.567928142 | 2.58E-08 | 1.40E-06 |
| 0.124183804 | 5.558543544 | 2.72E-08 | 1.47E-06 |
| 1.345048398 | 5.555928678 | 2.76E-08 | 1.49E-06 |
| 0.123283699 | 5.554391893 | 2.79E-08 | 1.50E-06 |
| 0.350618085 | 5.552030784 | 2.82E-08 | 1.52E-06 |
| 0.327611483 | 5.551111513 | 2.84E-08 | 1.53E-06 |
| 0.129607016 | 5.549685581 | 2.86E-08 | 1.54E-06 |
| 0.424787485 | 5.54850287 | 2.88E-08 | 1.55E-06 |
| 0.091190965 | 5.545333594 | 2.93E-08 | 1.57E-06 |
| 0.126411933 | 5.544069355 | 2.96E-08 | 1.58E-06 |
| 0.175718056 | 5.543999148 | 2.96E-08 | 1.58E-06 |
| 0.06831065 | 5.539563127 | 3.03E-08 | 1.62E-06 |
| 0.094861217 | -5.533593147 | 3.14E-08 | 1.67E-06 |
| 0.084145705 | 5.532658524 | 3.15E-08 | 1.68E-06 |
| 0.074692257 | 5.527455101 | 3.25E-08 | 1.73E-06 |

| | | | |
|---|---|---|---|
| 0.38047195 | 5.527015273 | 3.26E-08 | 1.73E-06 |
| 0.133761953 | 5.522200009 | 3.35E-08 | 1.78E-06 |
| 0.333554024 | -5.516307945 | 3.46E-08 | 1.84E-06 |
| 0.211014944 | -5.513961128 | 3.51E-08 | 1.86E-06 |
| 0.088606358 | -5.513578144 | 3.52E-08 | 1.86E-06 |
| 0.078716308 | -5.512325394 | 3.54E-08 | 1.87E-06 |
| 0.11230139 | -5.511892127 | 3.55E-08 | 1.87E-06 |
| 0.11179846 | 5.509795399 | 3.59E-08 | 1.89E-06 |
| 0.103809048 | 5.50933973 | 3.60E-08 | 1.89E-06 |
| 0.123584564 | 5.508640278 | 3.62E-08 | 1.90E-06 |
| 0.168896592 | 5.50819551 | 3.63E-08 | 1.90E-06 |
| 0.07186427 | -5.50772373 | 3.64E-08 | 1.90E-06 |
| 0.743593138 | 5.506648054 | 3.66E-08 | 1.91E-06 |
| 0.076280905 | -5.506578058 | 3.66E-08 | 1.91E-06 |
| 0.142993959 | 5.506462035 | 3.66E-08 | 1.91E-06 |
| 0.07752199 | 5.502942845 | 3.74E-08 | 1.94E-06 |
| 1.311779391 | 5.502941406 | 3.74E-08 | 1.94E-06 |
| 0.168232728 | -5.499376596 | 3.81E-08 | 1.98E-06 |
| 0.2752893 | 5.490999482 | 4.00E-08 | 2.08E-06 |
| 0.076366579 | 5.487034071 | 4.09E-08 | 2.12E-06 |
| 0.258553904 | -5.483850297 | 4.16E-08 | 2.16E-06 |
| 0.217486353 | 5.478754884 | 4.28E-08 | 2.22E-06 |
| 0.285985739 | -5.470004336 | 4.50E-08 | 2.32E-06 |
| 0.335771799 | 5.46750678 | 4.56E-08 | 2.35E-06 |
| 0.16440337 | -5.46607888 | 4.60E-08 | 2.37E-06 |
| 0.234438472 | 5.466043535 | 4.60E-08 | 2.37E-06 |
| 0.406874079 | 5.463130216 | 4.68E-08 | 2.40E-06 |
| 0.110622647 | 5.462383002 | 4.70E-08 | 2.41E-06 |
| 0.388653946 | -5.458771259 | 4.79E-08 | 2.46E-06 |
| 0.051261058 | 5.457404777 | 4.83E-08 | 2.47E-06 |
| 0.10796285 | -5.447702266 | 5.10E-08 | 2.61E-06 |
| 0.520895888 | -5.443853909 | 5.21E-08 | 2.66E-06 |
| 0.160073733 | 5.442796285 | 5.25E-08 | 2.68E-06 |
| 1.536758376 | -5.435885229 | 5.45E-08 | 2.78E-06 |
| 0.074813535 | -5.435469949 | 5.47E-08 | 2.78E-06 |
| 0.223298613 | -5.433613082 | 5.52E-08 | 2.81E-06 |
| 0.182590313 | 5.43163097 | 5.58E-08 | 2.83E-06 |
| 0.105433026 | -5.429417857 | 5.65E-08 | 2.87E-06 |
| 0.101492307 | -5.425073434 | 5.79E-08 | 2.93E-06 |
| 0.093280391 | 5.423639325 | 5.84E-08 | 2.95E-06 |
| 0.08872406 | 5.42156911 | 5.91E-08 | 2.98E-06 |
| 0.080878134 | 5.421112429 | 5.92E-08 | 2.99E-06 |
| 0.30857353 | 5.417216768 | 6.05E-08 | 3.05E-06 |
| 0.11516471 | -5.415211197 | 6.12E-08 | 3.08E-06 |
| 0.15102622 | 5.412720823 | 6.21E-08 | 3.12E-06 |

| | | | |
| --- | --- | --- | --- |
| 0.17166507 | 5.411722426 | 6.24E-08 | 3.13E-06 |
| 0.14135807 | -5.41164417 | 6.24E-08 | 3.13E-06 |
| 0.21438088 | -5.40757501 | 6.39E-08 | 3.19E-06 |
| 0.09045598 | 5.407569066 | 6.39E-08 | 3.19E-06 |
| 0.992907236 | -5.401625226 | 6.60E-08 | 3.30E-06 |
| 0.487116618 | 5.396367341 | 6.80E-08 | 3.39E-06 |
| 0.170501258 | 5.396183691 | 6.81E-08 | 3.39E-06 |
| 0.104065117 | 5.39572744 | 6.82E-08 | 3.39E-06 |
| 0.184431585 | 5.395563953 | 6.83E-08 | 3.39E-06 |
| 0.058234945 | 5.395427129 | 6.84E-08 | 3.39E-06 |
| 0.297181263 | 5.393861981 | 6.90E-08 | 3.42E-06 |
| 0.155700033 | 5.390923405 | 7.01E-08 | 3.47E-06 |
| 0.115194475 | 5.390638354 | 7.02E-08 | 3.47E-06 |
| 0.115292761 | 5.390364724 | 7.03E-08 | 3.47E-06 |
| 0.121265361 | -5.38652342 | 7.18E-08 | 3.54E-06 |
| 0.177140884 | -5.386266598 | 7.19E-08 | 3.55E-06 |
| 0.087336096 | 5.385167032 | 7.24E-08 | 3.56E-06 |
| 0.077348179 | 5.384395047 | 7.27E-08 | 3.57E-06 |
| 0.322287029 | 5.379122738 | 7.48E-08 | 3.68E-06 |
| 0.325580003 | -5.377664958 | 7.55E-08 | 3.70E-06 |
| 1.476905944 | 5.37641107 | 7.60E-08 | 3.72E-06 |
| 0.189051359 | 5.369573643 | 7.89E-08 | 3.86E-06 |
| 0.072822071 | 5.368826478 | 7.93E-08 | 3.87E-06 |
| 0.143394962 | -5.367159698 | 8.00E-08 | 3.90E-06 |
| 0.064048886 | 5.36444005 | 8.12E-08 | 3.96E-06 |
| 0.166853836 | 5.36111831 | 8.27E-08 | 4.03E-06 |
| 0.1540903 | 5.350287512 | 8.78E-08 | 4.27E-06 |
| 0.551849018 | 5.348819716 | 8.85E-08 | 4.30E-06 |
| 0.927221306 | -5.348408328 | 8.87E-08 | 4.31E-06 |
| 0.163091456 | 5.346750565 | 8.95E-08 | 4.34E-06 |
| 0.060371494 | 5.343140611 | 9.13E-08 | 4.42E-06 |
| 0.209738146 | 5.342680591 | 9.16E-08 | 4.43E-06 |
| 0.080025864 | 5.341567833 | 9.21E-08 | 4.45E-06 |
| 0.404032254 | -5.341252525 | 9.23E-08 | 4.45E-06 |
| 0.173630788 | 5.341229032 | 9.23E-08 | 4.45E-06 |
| 0.219074906 | 5.340722134 | 9.26E-08 | 4.45E-06 |
| 0.259285333 | 5.340343018 | 9.28E-08 | 4.46E-06 |
| 0.136936357 | 5.340067663 | 9.29E-08 | 4.46E-06 |
| 0.071975144 | 5.338022845 | 9.40E-08 | 4.51E-06 |
| 0.219963032 | -5.336832403 | 9.46E-08 | 4.53E-06 |
| 0.083956122 | 5.335307427 | 9.54E-08 | 4.56E-06 |
| 0.100903555 | 5.334738588 | 9.57E-08 | 4.57E-06 |
| 0.224850733 | 5.333633403 | 9.63E-08 | 4.59E-06 |
| 0.217414184 | 5.332726402 | 9.67E-08 | 4.61E-06 |
| 1.439676474 | 5.32999237 | 9.82E-08 | 4.68E-06 |

| | | | |
| --- | --- | --- | --- |
| 0.17234667 | 5.325028389 | 1.01E-07 | 4.80E-06 |
| 0.107449599 | -5.321915595 | 1.03E-07 | 4.88E-06 |
| 0.310098857 | 5.320087898 | 1.04E-07 | 4.92E-06 |
| 0.190719539 | 5.315306807 | 1.06E-07 | 5.05E-06 |
| 0.367959057 | 5.310022986 | 1.10E-07 | 5.19E-06 |
| 0.180331723 | -5.306474667 | 1.12E-07 | 5.28E-06 |
| 0.126830938 | 5.304410247 | 1.13E-07 | 5.34E-06 |
| 0.104181524 | 5.304283803 | 1.13E-07 | 5.34E-06 |
| 0.153295155 | -5.298383444 | 1.17E-07 | 5.50E-06 |
| 0.311557179 | 5.296927295 | 1.18E-07 | 5.54E-06 |
| 0.118125011 | -5.294481082 | 1.19E-07 | 5.61E-06 |
| 0.100330779 | 5.291369498 | 1.21E-07 | 5.70E-06 |
| 1.357670172 | 5.2850163 | 1.26E-07 | 5.89E-06 |
| 0.06928798 | 5.278279102 | 1.30E-07 | 6.10E-06 |
| 0.123443743 | -5.278207854 | 1.30E-07 | 6.10E-06 |
| 0.105904718 | 5.277395629 | 1.31E-07 | 6.12E-06 |
| 0.11383641 | -5.274936346 | 1.33E-07 | 6.19E-06 |
| 0.267906763 | 5.274884565 | 1.33E-07 | 6.19E-06 |
| 0.107797755 | 5.269530772 | 1.37E-07 | 6.37E-06 |
| 1.397447839 | 5.268175181 | 1.38E-07 | 6.41E-06 |
| 0.109370425 | 5.267361708 | 1.38E-07 | 6.43E-06 |
| 0.105249758 | -5.260958274 | 1.43E-07 | 6.65E-06 |
| 0.143564832 | -5.259115207 | 1.45E-07 | 6.71E-06 |
| 0.152112337 | -5.255719303 | 1.47E-07 | 6.83E-06 |
| 0.151475616 | -5.253720939 | 1.49E-07 | 6.89E-06 |
| 0.070728282 | 5.248561238 | 1.53E-07 | 7.08E-06 |
| 0.075842643 | 5.244944379 | 1.56E-07 | 7.21E-06 |
| 0.114005474 | 5.242807347 | 1.58E-07 | 7.29E-06 |
| 0.18725292 | -5.241596577 | 1.59E-07 | 7.33E-06 |
| 0.244785202 | 5.238074926 | 1.62E-07 | 7.46E-06 |
| 0.161533761 | -5.236329742 | 1.64E-07 | 7.52E-06 |
| 0.289398108 | -5.23623793 | 1.64E-07 | 7.52E-06 |
| 0.177234323 | 5.232647922 | 1.67E-07 | 7.66E-06 |
| 0.28930741 | 5.232387376 | 1.67E-07 | 7.66E-06 |
| 0.123295815 | 5.229448441 | 1.70E-07 | 7.78E-06 |
| 0.130143444 | 5.220318616 | 1.79E-07 | 8.16E-06 |
| 0.119709861 | -5.219918644 | 1.79E-07 | 8.17E-06 |
| 0.247171058 | -5.218752617 | 1.80E-07 | 8.21E-06 |
| 0.139089054 | 5.217088569 | 1.82E-07 | 8.28E-06 |
| 0.151921447 | -5.215729755 | 1.83E-07 | 8.33E-06 |
| 0.146588028 | 5.214303784 | 1.85E-07 | 8.38E-06 |
| 0.081624718 | 5.212726182 | 1.86E-07 | 8.44E-06 |
| 0.253881619 | 5.212703468 | 1.86E-07 | 8.44E-06 |
| 0.078926507 | 5.205596436 | 1.93E-07 | 8.76E-06 |
| 0.109386207 | -5.202264093 | 1.97E-07 | 8.90E-06 |

| | | | |
|---|---|---|---|
| 0.145958649 | 5.197490652 | 2.02E-07 | 9.13E-06 |
| 0.125674062 | 5.190838201 | 2.09E-07 | 9.45E-06 |
| 0.067175479 | 5.187178816 | 2.14E-07 | 9.62E-06 |
| 0.166338629 | -5.185044638 | 2.16E-07 | 9.72E-06 |
| 0.260455056 | 5.182956122 | 2.18E-07 | 9.82E-06 |
| 0.285234177 | -5.180789698 | 2.21E-07 | 9.93E-06 |
| 0.217627223 | 5.179231568 | 2.23E-07 | 1.00E-05 |
| 0.087831902 | 5.176298117 | 2.26E-07 | 1.01E-05 |
| 0.137616519 | -5.171367158 | 2.32E-07 | 1.04E-05 |
| 0.245679087 | -5.168049364 | 2.37E-07 | 1.06E-05 |
| 0.244063028 | -5.164887772 | 2.41E-07 | 1.07E-05 |
| 0.629109043 | 5.162203952 | 2.44E-07 | 1.09E-05 |
| 0.272444671 | 5.161378087 | 2.45E-07 | 1.09E-05 |
| 0.534773228 | 5.157478557 | 2.50E-07 | 1.11E-05 |
| 0.328233466 | 5.157324935 | 2.51E-07 | 1.11E-05 |
| 0.369855663 | 5.157132375 | 2.51E-07 | 1.11E-05 |
| 0.219999237 | -5.155302295 | 2.53E-07 | 1.12E-05 |
| 0.085154931 | -5.147484357 | 2.64E-07 | 1.17E-05 |
| 0.056620531 | 5.144593999 | 2.68E-07 | 1.19E-05 |
| 0.155756702 | -5.144580472 | 2.68E-07 | 1.19E-05 |
| 0.253570921 | 5.138449714 | 2.77E-07 | 1.22E-05 |
| 0.120021315 | -5.135871621 | 2.81E-07 | 1.24E-05 |
| 0.117600269 | 5.135135751 | 2.82E-07 | 1.24E-05 |
| 0.125240612 | 5.135090935 | 2.82E-07 | 1.24E-05 |
| 0.12591345 | 5.133488643 | 2.84E-07 | 1.25E-05 |
| 0.073538981 | -5.131849101 | 2.87E-07 | 1.26E-05 |
| 0.183638226 | 5.131701122 | 2.87E-07 | 1.26E-05 |
| 0.29312801 | 5.130992738 | 2.88E-07 | 1.26E-05 |
| 0.076353792 | -5.128421611 | 2.92E-07 | 1.28E-05 |
| 0.127709682 | 5.1282972 | 2.92E-07 | 1.28E-05 |
| 0.137027737 | -5.127731635 | 2.93E-07 | 1.28E-05 |
| 0.075183188 | 5.12765107 | 2.93E-07 | 1.28E-05 |
| 0.117550255 | -5.127196888 | 2.94E-07 | 1.28E-05 |
| 0.149447323 | 5.125284196 | 2.97E-07 | 1.29E-05 |
| 0.209163178 | 5.122040431 | 3.02E-07 | 1.32E-05 |
| 0.28988788 | -5.115972815 | 3.12E-07 | 1.36E-05 |
| 0.068163723 | 5.1153511 | 3.13E-07 | 1.36E-05 |
| 0.350251081 | 5.111514556 | 3.20E-07 | 1.39E-05 |
| 1.547384048 | 5.110061675 | 3.22E-07 | 1.40E-05 |
| 0.098938408 | -5.107264085 | 3.27E-07 | 1.42E-05 |
| 0.083278471 | 5.103950607 | 3.33E-07 | 1.44E-05 |
| 0.174232372 | 5.100275339 | 3.39E-07 | 1.47E-05 |
| 0.076728772 | 5.099230463 | 3.41E-07 | 1.47E-05 |
| 0.156145718 | -5.096820591 | 3.45E-07 | 1.49E-05 |
| 0.13828782 | -5.096258245 | 3.46E-07 | 1.49E-05 |

| | | | |
|---|---|---|---|
| 0.25769163 | 5.09439221 | 3.50E-07 | 1.51E-05 |
| 0.23418136 | -5.093547592 | 3.51E-07 | 1.51E-05 |
| 0.241952982 | -5.091519369 | 3.55E-07 | 1.52E-05 |
| 0.113663915 | 5.091411128 | 3.55E-07 | 1.52E-05 |
| 0.279996723 | 5.091002002 | 3.56E-07 | 1.53E-05 |
| 0.082152884 | -5.087509412 | 3.63E-07 | 1.55E-05 |
| 0.109022276 | 5.073771288 | 3.90E-07 | 1.67E-05 |
| 0.274831023 | 5.072212767 | 3.93E-07 | 1.68E-05 |
| 0.115791033 | 5.071737626 | 3.94E-07 | 1.68E-05 |
| 0.088194614 | -5.071465773 | 3.95E-07 | 1.68E-05 |
| 0.10429443 | -5.071289781 | 3.95E-07 | 1.68E-05 |
| 0.106144882 | 5.07058248 | 3.97E-07 | 1.69E-05 |
| 0.140174165 | 5.068850823 | 4.00E-07 | 1.70E-05 |
| 1.563930911 | 5.066032298 | 4.06E-07 | 1.72E-05 |
| 0.287226363 | -5.063407226 | 4.12E-07 | 1.75E-05 |
| 0.092429966 | 5.062241053 | 4.14E-07 | 1.75E-05 |
| 0.129078408 | 5.059706177 | 4.20E-07 | 1.78E-05 |
| 0.083515147 | 5.057997059 | 4.24E-07 | 1.79E-05 |
| 0.15555101 | -5.053217497 | 4.34E-07 | 1.83E-05 |
| 0.120163947 | 5.05269074 | 4.36E-07 | 1.84E-05 |
| 0.174445673 | 5.0467166 | 4.49E-07 | 1.89E-05 |
| 1.416979728 | -5.045388453 | 4.53E-07 | 1.90E-05 |
| 0.159986266 | 5.04295154 | 4.58E-07 | 1.93E-05 |
| 0.151123821 | -5.040087529 | 4.65E-07 | 1.95E-05 |
| 0.170376047 | 5.037644763 | 4.71E-07 | 1.98E-05 |
| 0.164220785 | 5.035583068 | 4.76E-07 | 2.00E-05 |
| 0.132058336 | -5.033778271 | 4.81E-07 | 2.01E-05 |
| 1.510494752 | 5.031222958 | 4.87E-07 | 2.04E-05 |
| 0.095775389 | 5.030960365 | 4.88E-07 | 2.04E-05 |
| 0.345796354 | 5.029342671 | 4.92E-07 | 2.05E-05 |
| 0.34371181 | 5.027233901 | 4.98E-07 | 2.08E-05 |
| 0.213592148 | 5.026493045 | 5.00E-07 | 2.08E-05 |
| 0.31482864 | 5.026050942 | 5.01E-07 | 2.08E-05 |
| 0.9355305 | -5.026050709 | 5.01E-07 | 2.08E-05 |
| 0.10078495 | 5.024072736 | 5.06E-07 | 2.10E-05 |
| 0.058487161 | -5.023996346 | 5.06E-07 | 2.10E-05 |
| 0.119279039 | -5.023037229 | 5.09E-07 | 2.11E-05 |
| 0.119817704 | -5.02200918 | 5.11E-07 | 2.12E-05 |
| 0.090637358 | -5.018679587 | 5.20E-07 | 2.15E-05 |
| 0.109475818 | 5.018533162 | 5.21E-07 | 2.15E-05 |
| 0.09825014 | 5.015862431 | 5.28E-07 | 2.18E-05 |
| 0.199602215 | 5.013487629 | 5.35E-07 | 2.20E-05 |
| 0.062219896 | 5.01268453 | 5.37E-07 | 2.21E-05 |
| 0.165026748 | 5.012402455 | 5.38E-07 | 2.21E-05 |
| 0.083113982 | 5.011597709 | 5.40E-07 | 2.22E-05 |

| | | | |
| --- | --- | --- | --- |
| 0.266330173 | 5.011570201 | 5.40E-07 | 2.22E-05 |
| 0.286937932 | 5.010864578 | 5.42E-07 | 2.22E-05 |
| 0.263416561 | -5.010629359 | 5.43E-07 | 2.22E-05 |
| 0.12154363 | -5.009832411 | 5.45E-07 | 2.23E-05 |
| 0.113882512 | 5.00937998 | 5.46E-07 | 2.23E-05 |
| 0.091383288 | 5.009113133 | 5.47E-07 | 2.23E-05 |
| 0.087446944 | 5.008750588 | 5.48E-07 | 2.24E-05 |
| 0.372786181 | 5.007788249 | 5.51E-07 | 2.25E-05 |
| 1.108457446 | 5.007529843 | 5.51E-07 | 2.25E-05 |
| 0.095373464 | -5.007000991 | 5.53E-07 | 2.25E-05 |
| 0.105953402 | 5.005017872 | 5.59E-07 | 2.27E-05 |
| 0.15865715 | -5.001689328 | 5.68E-07 | 2.31E-05 |
| 0.222379196 | 5.001513759 | 5.69E-07 | 2.31E-05 |
| 0.496560877 | 4.996546166 | 5.84E-07 | 2.37E-05 |
| 0.150816187 | -4.994042522 | 5.91E-07 | 2.39E-05 |
| 0.103172598 | -4.992581023 | 5.96E-07 | 2.41E-05 |
| 0.676580128 | 4.991592018 | 5.99E-07 | 2.42E-05 |
| 0.27525062 | -4.984906838 | 6.20E-07 | 2.50E-05 |
| 0.141709349 | 4.981987857 | 6.29E-07 | 2.54E-05 |
| 0.114118971 | -4.973183608 | 6.59E-07 | 2.65E-05 |
| 0.06456467 | -4.973010238 | 6.59E-07 | 2.65E-05 |
| 0.165263035 | 4.969451499 | 6.71E-07 | 2.70E-05 |
| 0.099114213 | 4.967514831 | 6.78E-07 | 2.72E-05 |
| 0.103519771 | -4.960946114 | 7.02E-07 | 2.82E-05 |
| 0.158472198 | -4.95705514 | 7.16E-07 | 2.87E-05 |
| 0.084468568 | 4.952441579 | 7.33E-07 | 2.94E-05 |
| 0.405956855 | 4.948174911 | 7.49E-07 | 3.00E-05 |
| 0.192510345 | -4.945067033 | 7.61E-07 | 3.04E-05 |
| 0.096337222 | -4.942610972 | 7.71E-07 | 3.08E-05 |
| 0.086895028 | -4.938581494 | 7.87E-07 | 3.14E-05 |
| 0.134972158 | 4.925932967 | 8.40E-07 | 3.35E-05 |
| 0.165708721 | -4.920789859 | 8.62E-07 | 3.43E-05 |
| 0.086640192 | 4.919756704 | 8.67E-07 | 3.45E-05 |
| 0.091897683 | -4.919484556 | 8.68E-07 | 3.45E-05 |
| 0.168321443 | 4.917900456 | 8.75E-07 | 3.47E-05 |
| 0.201954808 | 4.914261548 | 8.91E-07 | 3.53E-05 |
| 0.141051566 | 4.910587075 | 9.08E-07 | 3.60E-05 |
| 0.144797411 | 4.910267901 | 9.10E-07 | 3.60E-05 |
| 0.172769917 | 4.909832677 | 9.12E-07 | 3.61E-05 |
| 0.234416805 | 4.908952117 | 9.16E-07 | 3.62E-05 |
| 0.340451858 | 4.902129053 | 9.48E-07 | 3.74E-05 |
| 0.334285653 | 4.897951771 | 9.68E-07 | 3.82E-05 |
| 0.199225507 | -4.891762407 | 9.99E-07 | 3.94E-05 |
| 0.18498333 | -4.887392711 | 1.02E-06 | 4.02E-05 |
| 0.110980251 | 4.88493929 | 1.03E-06 | 4.07E-05 |

| | | | |
|---|---|---|---|
| 0.093780214 | -4.880670286 | 1.06E-06 | 4.15E-05 |
| 0.215010051 | -4.880244026 | 1.06E-06 | 4.16E-05 |
| 0.382162497 | 4.877648138 | 1.07E-06 | 4.21E-05 |
| 0.40805696 | 4.875951053 | 1.08E-06 | 4.24E-05 |
| 0.081001198 | 4.875385705 | 1.09E-06 | 4.25E-05 |
| 0.085518587 | 4.87105866 | 1.11E-06 | 4.34E-05 |
| 0.418946015 | -4.869130885 | 1.12E-06 | 4.37E-05 |
| 0.091975788 | -4.869127762 | 1.12E-06 | 4.37E-05 |
| 0.152312374 | -4.866821201 | 1.13E-06 | 4.42E-05 |
| 0.113902955 | -4.865378352 | 1.14E-06 | 4.45E-05 |
| 0.242053521 | -4.865012402 | 1.14E-06 | 4.45E-05 |
| 0.089493581 | 4.863046661 | 1.16E-06 | 4.49E-05 |
| 0.158123156 | -4.861384685 | 1.17E-06 | 4.53E-05 |
| 0.136862336 | -4.860118658 | 1.17E-06 | 4.55E-05 |
| 0.192477891 | 4.857573178 | 1.19E-06 | 4.61E-05 |
| 0.328142168 | -4.850817549 | 1.23E-06 | 4.76E-05 |
| 0.169509466 | 4.850247508 | 1.23E-06 | 4.77E-05 |
| 0.088534014 | 4.846277491 | 1.26E-06 | 4.86E-05 |
| 0.175834794 | 4.84597763 | 1.26E-06 | 4.86E-05 |
| 0.138450523 | -4.845022699 | 1.27E-06 | 4.88E-05 |
| 0.127613465 | 4.840610564 | 1.29E-06 | 4.99E-05 |
| 0.485048636 | 4.840137087 | 1.30E-06 | 5.00E-05 |
| 0.153273943 | -4.836474867 | 1.32E-06 | 5.08E-05 |
| 0.867694757 | -4.834546056 | 1.33E-06 | 5.13E-05 |
| 0.55737559 | 4.832076312 | 1.35E-06 | 5.19E-05 |
| 0.073086876 | -4.831978072 | 1.35E-06 | 5.19E-05 |
| 0.217192856 | 4.831100296 | 1.36E-06 | 5.20E-05 |
| 0.082203313 | -4.830253423 | 1.36E-06 | 5.22E-05 |
| 0.23895891 | 4.827966158 | 1.38E-06 | 5.28E-05 |
| 0.105708406 | 4.827609235 | 1.38E-06 | 5.28E-05 |
| 0.109433005 | 4.825453957 | 1.40E-06 | 5.33E-05 |
| 0.342277988 | -4.823899416 | 1.41E-06 | 5.37E-05 |
| 0.1058275 | -4.823276143 | 1.41E-06 | 5.38E-05 |
| 0.079645869 | -4.818433858 | 1.45E-06 | 5.51E-05 |
| 0.125010651 | 4.815833111 | 1.47E-06 | 5.58E-05 |
| 0.252507431 | 4.810215389 | 1.51E-06 | 5.73E-05 |
| 2.063433431 | -4.809605781 | 1.51E-06 | 5.74E-05 |
| 0.377363966 | 4.808497245 | 1.52E-06 | 5.77E-05 |
| 0.185707421 | -4.805967029 | 1.54E-06 | 5.84E-05 |
| 0.122592185 | 4.803695166 | 1.56E-06 | 5.89E-05 |
| 0.1521709 | 4.803423085 | 1.56E-06 | 5.89E-05 |
| 0.178389979 | -4.803396513 | 1.56E-06 | 5.89E-05 |
| 1.094327238 | 4.801909109 | 1.57E-06 | 5.93E-05 |
| 0.05967525 | 4.801135624 | 1.58E-06 | 5.95E-05 |
| 2.083923664 | -4.7986531 | 1.60E-06 | 6.02E-05 |

| | | | |
| --- | --- | --- | --- |
| 0.093319253 | 4.797380294 | 1.61E-06 | 6.05E-05 |
| 0.080094004 | 4.788860543 | 1.68E-06 | 6.31E-05 |
| 0.093544673 | 4.788096002 | 1.68E-06 | 6.33E-05 |
| 0.115422072 | -4.787559728 | 1.69E-06 | 6.34E-05 |
| 0.341578853 | 4.786281901 | 1.70E-06 | 6.37E-05 |
| 0.162125349 | 4.783029299 | 1.73E-06 | 6.47E-05 |
| 0.147479207 | 4.776576456 | 1.78E-06 | 6.67E-05 |
| 0.12574912 | 4.776443747 | 1.78E-06 | 6.67E-05 |
| 0.079758989 | 4.775944384 | 1.79E-06 | 6.68E-05 |
| 0.103986694 | -4.77550345 | 1.79E-06 | 6.69E-05 |
| 2.085258266 | -4.775283978 | 1.79E-06 | 6.69E-05 |
| 0.207421126 | -4.774291107 | 1.80E-06 | 6.72E-05 |
| 0.086229021 | -4.773453398 | 1.81E-06 | 6.74E-05 |
| 0.14167043 | -4.771441814 | 1.83E-06 | 6.80E-05 |
| 0.35614817 | 4.764474904 | 1.89E-06 | 7.04E-05 |
| 0.264251724 | 4.759656799 | 1.94E-06 | 7.20E-05 |
| 0.091675273 | 4.758146689 | 1.95E-06 | 7.25E-05 |
| 0.208306776 | -4.75448706 | 1.99E-06 | 7.37E-05 |
| 1.034865466 | -4.747791181 | 2.06E-06 | 7.62E-05 |
| 0.205289757 | -4.747452872 | 2.06E-06 | 7.62E-05 |
| 0.151686759 | 4.747278855 | 2.06E-06 | 7.62E-05 |
| 0.19232081 | -4.745716071 | 2.08E-06 | 7.67E-05 |
| 0.205988131 | -4.744944968 | 2.09E-06 | 7.69E-05 |
| 0.184850036 | 4.741054833 | 2.13E-06 | 7.84E-05 |
| 0.169991253 | -4.739418483 | 2.14E-06 | 7.89E-05 |
| 0.150706889 | 4.737624029 | 2.16E-06 | 7.96E-05 |
| 0.143525015 | 4.731790311 | 2.23E-06 | 8.18E-05 |
| 0.162152638 | 4.730533051 | 2.24E-06 | 8.22E-05 |
| 0.090053174 | 4.728448447 | 2.26E-06 | 8.30E-05 |
| 0.236538442 | 4.727900511 | 2.27E-06 | 8.32E-05 |
| 0.229748951 | -4.727719661 | 2.27E-06 | 8.32E-05 |
| 0.170859717 | 4.726864834 | 2.28E-06 | 8.34E-05 |
| 0.133862409 | 4.726428981 | 2.29E-06 | 8.35E-05 |
| 0.242479621 | 4.721921835 | 2.34E-06 | 8.53E-05 |
| 0.193395123 | 4.721557347 | 2.34E-06 | 8.54E-05 |
| 0.105824363 | 4.721486006 | 2.34E-06 | 8.54E-05 |
| 0.460118374 | 4.72043476 | 2.35E-06 | 8.57E-05 |
| 0.165601071 | 4.717461013 | 2.39E-06 | 8.69E-05 |
| 0.216663377 | 4.714505339 | 2.42E-06 | 8.81E-05 |
| 0.290883263 | -4.714388473 | 2.42E-06 | 8.81E-05 |
| 0.08007396 | -4.711462317 | 2.46E-06 | 8.93E-05 |
| 0.129470496 | -4.711304032 | 2.46E-06 | 8.93E-05 |
| 0.087733064 | 4.709146855 | 2.49E-06 | 9.01E-05 |
| 0.484804389 | 4.7071445 | 2.51E-06 | 9.10E-05 |
| 0.825898943 | 4.706456306 | 2.52E-06 | 9.12E-05 |

| | | | |
|---|---|---|---|
| 0.146904884 | -4.705427344 | 2.53E-06 | 9.16E-05 |
| 0.128666311 | 4.704495603 | 2.54E-06 | 9.19E-05 |
| 0.169238671 | 4.704373212 | 2.55E-06 | 9.19E-05 |
| 0.154576711 | -4.703292255 | 2.56E-06 | 9.23E-05 |
| 0.063195525 | 4.699791951 | 2.60E-06 | 9.38E-05 |
| 0.083701082 | 4.698287642 | 2.62E-06 | 9.44E-05 |
| 0.488900883 | 4.695269847 | 2.66E-06 | 9.57E-05 |
| 0.133703951 | -4.691541152 | 2.71E-06 | 9.73E-05 |
| 0.115843118 | 4.691469273 | 2.71E-06 | 9.73E-05 |
| 0.091040633 | 4.68931576 | 2.74E-06 | 9.83E-05 |
| 0.297731126 | 4.68736545 | 2.77E-06 | 9.91E-05 |
| 0.328928433 | 4.687251373 | 2.77E-06 | 9.91E-05 |
| 0.643394672 | 4.68582734 | 2.79E-06 | 9.97E-05 |
| 0.0787798 | -4.685499642 | 2.79E-06 | 9.98E-05 |
| 0.048507211 | 4.681945723 | 2.84E-06 | 0.000101436 |
| 0.122262945 | -4.6817666 | 2.84E-06 | 0.000101436 |
| 0.072236576 | 4.67619477 | 2.92E-06 | 0.000104138 |
| 0.122502667 | 4.673050317 | 2.97E-06 | 0.000105653 |
| 0.313311542 | -4.671737809 | 2.99E-06 | 0.000106238 |
| 0.650138113 | -4.67089819 | 3.00E-06 | 0.00010658 |
| 0.170902593 | -4.668229208 | 3.04E-06 | 0.000107879 |
| 2.111056617 | -4.66783287 | 3.04E-06 | 0.000107993 |
| 0.13997405 | 4.667354809 | 3.05E-06 | 0.00010815 |
| 0.252657924 | 4.66533286 | 3.08E-06 | 0.000109124 |
| 0.351344278 | 4.664704473 | 3.09E-06 | 0.000109363 |
| 0.175434375 | -4.658661134 | 3.18E-06 | 0.00011244 |
| 0.376085445 | 4.658637904 | 3.18E-06 | 0.00011244 |
| 0.098439539 | 4.658040148 | 3.19E-06 | 0.000112669 |
| 0.198028352 | 4.657354654 | 3.20E-06 | 0.000112946 |
| 0.143208522 | 4.65509959 | 3.24E-06 | 0.00011409 |
| 0.311802199 | 4.654082178 | 3.25E-06 | 0.000114556 |
| 0.850828666 | 4.649808552 | 3.32E-06 | 0.000116816 |
| 0.104422967 | 4.649697256 | 3.32E-06 | 0.000116816 |
| 0.138622554 | -4.637946672 | 3.52E-06 | 0.00012355 |
| 0.230118059 | 4.635638148 | 3.56E-06 | 0.000124829 |
| 0.082446418 | 4.635262567 | 3.56E-06 | 0.000124948 |
| 0.113860647 | -4.634957055 | 3.57E-06 | 0.000125025 |
| 0.072796776 | -4.633169307 | 3.60E-06 | 0.000126001 |
| 0.527829145 | 4.631028652 | 3.64E-06 | 0.000127182 |
| 0.113857338 | 4.630883084 | 3.64E-06 | 0.000127182 |
| 1.563574291 | 4.630356093 | 3.65E-06 | 0.000127396 |
| 0.083996642 | -4.629982266 | 3.66E-06 | 0.000127517 |
| 0.048485318 | -4.629495124 | 3.67E-06 | 0.000127708 |
| 0.167461717 | 4.629220489 | 3.67E-06 | 0.000127768 |
| 0.150517786 | 4.627530036 | 3.70E-06 | 0.000128705 |

| | | | |
|---|---|---|---|
| 0.0902147 | 4.626136884 | 3.73E-06 | 0.000129391 |
| 0.185358272 | 4.626073392 | 3.73E-06 | 0.000129391 |
| 0.054876186 | 4.62513971 | 3.74E-06 | 0.000129865 |
| 0.07826839 | 4.622208226 | 3.80E-06 | 0.000131602 |
| 0.0629905 | 4.621737958 | 3.81E-06 | 0.000131788 |
| 0.117437812 | 4.621440911 | 3.81E-06 | 0.000131865 |
| 0.101593951 | -4.620765005 | 3.82E-06 | 0.000132183 |
| 0.054531309 | 4.618900473 | 3.86E-06 | 0.000133262 |
| 0.19541037 | 4.616835552 | 3.90E-06 | 0.000134481 |
| 0.132935727 | 4.616493218 | 3.90E-06 | 0.000134588 |
| 0.06702002 | -4.613319013 | 3.96E-06 | 0.000136455 |
| 0.119683833 | 4.613280712 | 3.96E-06 | 0.000136455 |
| 0.277613232 | -4.613061021 | 3.97E-06 | 0.000136484 |
| 0.128086487 | 4.611729427 | 3.99E-06 | 0.000137245 |
| 0.111423343 | 4.610503479 | 4.02E-06 | 0.00013794 |
| 0.258974689 | -4.60882673 | 4.05E-06 | 0.00013894 |
| 0.064538831 | 4.608054102 | 4.06E-06 | 0.000139339 |
| 0.078372377 | 4.607266934 | 4.08E-06 | 0.00013975 |
| 2.126380492 | 4.606007269 | 4.10E-06 | 0.000140362 |
| 2.126380492 | 4.606007269 | 4.10E-06 | 0.000140362 |
| 0.17398058 | 4.602524167 | 4.17E-06 | 0.000142611 |
| 0.10427505 | 4.599512894 | 4.23E-06 | 0.000144566 |
| 0.082769023 | 4.598790902 | 4.25E-06 | 0.000144946 |
| 1.13996071 | -4.59633532 | 4.30E-06 | 0.000146541 |
| 0.18461197 | -4.594631977 | 4.34E-06 | 0.00014762 |
| 2.108722747 | -4.593508784 | 4.36E-06 | 0.000148293 |
| 0.105247 | 4.590672693 | 4.42E-06 | 0.000150197 |
| 0.513353475 | 4.589689144 | 4.44E-06 | 0.00015078 |
| 0.227780957 | 4.588780772 | 4.46E-06 | 0.000151311 |
| 0.361168518 | 4.587464232 | 4.49E-06 | 0.000152066 |
| 0.085420274 | 4.587309803 | 4.49E-06 | 0.000152066 |
| 0.100473492 | 4.587219337 | 4.49E-06 | 0.000152066 |
| 0.177094636 | -4.582703146 | 4.59E-06 | 0.000155259 |
| 0.505492347 | 4.581508311 | 4.62E-06 | 0.000156019 |
| 0.084726577 | 4.579855757 | 4.65E-06 | 0.000157127 |
| 0.155124444 | -4.579589652 | 4.66E-06 | 0.000157196 |
| 0.15135593 | 4.577957869 | 4.70E-06 | 0.000158296 |
| 0.092521976 | -4.576192893 | 4.74E-06 | 0.000159504 |
| 0.060871699 | 4.574500679 | 4.77E-06 | 0.000160665 |
| 2.105629193 | -4.573084981 | 4.81E-06 | 0.000161621 |
| 0.124595051 | 4.570093057 | 4.88E-06 | 0.000163811 |
| 0.523685193 | -4.56951989 | 4.89E-06 | 0.000164124 |
| 0.264881693 | -4.567997143 | 4.92E-06 | 0.000165184 |
| 0.09867279 | 4.567381531 | 4.94E-06 | 0.000165533 |
| 0.138549424 | 4.562621566 | 5.05E-06 | 0.000169174 |

| | | | |
|---|---|---|---|
| 0.179747039 | 4.562471428 | 5.06E-06 | 0.000169174 |
| 0.099083845 | -4.558278991 | 5.16E-06 | 0.000172444 |
| 0.080375607 | 4.555115334 | 5.24E-06 | 0.000174916 |
| 0.286482768 | 4.554541409 | 5.25E-06 | 0.000175096 |
| 0.098032114 | -4.554496187 | 5.25E-06 | 0.000175096 |
| 0.095579341 | 4.554381015 | 5.25E-06 | 0.000175096 |
| 2.161326502 | -4.547027662 | 5.44E-06 | 0.000181176 |
| 0.094965074 | 4.544053529 | 5.52E-06 | 0.000183571 |
| 0.093004883 | -4.543916231 | 5.52E-06 | 0.000183571 |
| 0.066208541 | 4.54346596 | 5.53E-06 | 0.000183789 |
| 0.062136176 | 4.543322533 | 5.54E-06 | 0.000183789 |
| 0.263183049 | -4.542326121 | 5.56E-06 | 0.000184509 |
| 0.118756915 | -4.541410455 | 5.59E-06 | 0.000185147 |
| 0.206602865 | 4.541255901 | 5.59E-06 | 0.000185147 |
| 0.153204043 | -4.536884932 | 5.71E-06 | 0.00018887 |
| 0.333027659 | 4.534819453 | 5.77E-06 | 0.000190573 |
| 0.054638831 | 4.534130805 | 5.78E-06 | 0.00019104 |
| 0.147456647 | -4.533705459 | 5.80E-06 | 0.00019127 |
| 0.122052444 | -4.532837829 | 5.82E-06 | 0.000191902 |
| 0.107612406 | 4.531683919 | 5.85E-06 | 0.000192797 |
| 0.094223563 | 4.528239017 | 5.95E-06 | 0.000195808 |
| 0.087875531 | 4.524025866 | 6.07E-06 | 0.000199587 |
| 0.19376082 | -4.523434166 | 6.08E-06 | 0.000199984 |
| 2.161974582 | -4.523081766 | 6.09E-06 | 0.000200156 |
| 0.061968436 | 4.522869376 | 6.10E-06 | 0.000200195 |
| 0.586216651 | -4.522014307 | 6.13E-06 | 0.000200844 |
| 0.191524169 | 4.520709798 | 6.16E-06 | 0.000201923 |
| 0.128528818 | 4.519470318 | 6.20E-06 | 0.000202945 |
| 0.120654025 | 4.51863401 | 6.22E-06 | 0.000203584 |
| 0.08562312 | -4.518074271 | 6.24E-06 | 0.000203959 |
| 0.141935247 | 4.514689223 | 6.34E-06 | 0.000207077 |
| 2.14043812 | 4.513041068 | 6.39E-06 | 0.000208526 |
| 0.222193032 | -4.510954707 | 6.45E-06 | 0.000210419 |
| 0.157554064 | 4.510057003 | 6.48E-06 | 0.000211142 |
| 0.126175987 | 4.505770586 | 6.61E-06 | 0.00021526 |
| 0.801532438 | 4.505617853 | 6.62E-06 | 0.00021526 |
| 0.188125124 | 4.504718238 | 6.65E-06 | 0.000216001 |
| 0.136622118 | 4.497285011 | 6.88E-06 | 0.000223511 |
| 0.11424236 | 4.496990378 | 6.89E-06 | 0.000223642 |
| 0.411594777 | -4.496082748 | 6.92E-06 | 0.000224419 |
| 0.144196821 | -4.494279829 | 6.98E-06 | 0.000226148 |
| 0.149544163 | 4.493435019 | 7.01E-06 | 0.000226867 |
| 0.123266017 | -4.490558089 | 7.10E-06 | 0.00022977 |
| 0.124236989 | -4.489495924 | 7.14E-06 | 0.000230735 |
| 0.229790636 | -4.48731934 | 7.21E-06 | 0.000232919 |

| | | | |
|---|---|---|---|
| 0.350494817 | -4.486998879 | 7.22E-06 | 0.000233085 |
| 0.127580608 | 4.48621673 | 7.25E-06 | 0.000233756 |
| 0.264424015 | -4.485291607 | 7.28E-06 | 0.000234587 |
| 0.26489324 | 4.484523532 | 7.31E-06 | 0.000234997 |
| 1.081080226 | 4.484506156 | 7.31E-06 | 0.000234997 |
| 0.10635171 | -4.484412621 | 7.31E-06 | 0.000234997 |
| 0.102467941 | -4.47985382 | 7.47E-06 | 0.000239883 |
| 0.125617458 | 4.479396226 | 7.49E-06 | 0.000240208 |
| 0.092891937 | 4.477316642 | 7.56E-06 | 0.000242313 |
| 0.109672646 | -4.477196548 | 7.56E-06 | 0.000242313 |
| 0.147321898 | 4.476464996 | 7.59E-06 | 0.000242953 |
| 0.24855344 | -4.473550768 | 7.69E-06 | 0.000246095 |
| 0.203737668 | 4.472058366 | 7.75E-06 | 0.000247625 |
| 0.193477334 | 4.463344849 | 8.07E-06 | 0.000257714 |
| 1.407765897 | -4.462860705 | 8.09E-06 | 0.000258094 |
| 0.110420711 | 4.462458364 | 8.10E-06 | 0.000258377 |
| 0.233022941 | 4.461986989 | 8.12E-06 | 0.000258743 |
| 0.173295747 | -4.457685089 | 8.28E-06 | 0.000263589 |
| 2.246216327 | 4.457674166 | 8.29E-06 | 0.000263589 |
| 0.123550076 | -4.456790077 | 8.32E-06 | 0.000264471 |
| 0.111516535 | -4.4546311 | 8.40E-06 | 0.000266937 |
| 0.098355407 | -4.454257897 | 8.42E-06 | 0.000267193 |
| 0.114937675 | -4.453569152 | 8.45E-06 | 0.000267843 |
| 0.239129499 | 4.452765574 | 8.48E-06 | 0.000268638 |
| 0.12835552 | -4.452578878 | 8.48E-06 | 0.000268663 |
| 0.051450209 | 4.448559791 | 8.64E-06 | 0.000273525 |
| 0.158337954 | 4.446918629 | 8.71E-06 | 0.000275408 |
| 0.122297231 | 4.445395966 | 8.77E-06 | 0.000277151 |
| 0.330862791 | 4.443125204 | 8.87E-06 | 0.000279876 |
| 0.272138903 | -4.442348641 | 8.90E-06 | 0.00028067 |
| 0.258722306 | 4.441438694 | 8.94E-06 | 0.000281641 |
| 0.173543462 | -4.441168896 | 8.95E-06 | 0.000281776 |
| 0.118718001 | 4.437660189 | 9.09E-06 | 0.000286186 |
| 0.074824525 | 4.437235228 | 9.11E-06 | 0.000286446 |
| 0.255966748 | 4.437131469 | 9.12E-06 | 0.000286446 |
| 2.178521541 | 4.436426526 | 9.15E-06 | 0.000287163 |
| 0.249367557 | 4.435500986 | 9.19E-06 | 0.000288177 |
| 0.121235535 | -4.434897293 | 9.21E-06 | 0.000288763 |
| 0.209557783 | -4.432533994 | 9.31E-06 | 0.000291723 |
| 0.186598739 | 4.430697679 | 9.39E-06 | 0.000293992 |
| 0.159018544 | 4.429262672 | 9.46E-06 | 0.000295727 |
| 0.469281938 | 4.427268834 | 9.54E-06 | 0.000298243 |
| 0.112807907 | -4.426378352 | 9.58E-06 | 0.000299247 |
| 0.286864636 | 4.423448495 | 9.71E-06 | 0.000303103 |
| 0.708155681 | 4.41717336 | 1.00E-05 | 0.000311795 |

| | | | |
|---|---|---|---|
| 0.301789199 | -4.416027603 | 1.01E-05 | 0.000313211 |
| 0.15414078 | -4.415758585 | 1.01E-05 | 0.00031336 |
| 0.096776253 | -4.414036484 | 1.01E-05 | 0.000315623 |
| 0.098960251 | -4.41241805 | 1.02E-05 | 0.000317749 |
| 0.157061378 | -4.412196202 | 1.02E-05 | 0.000317832 |
| 0.146865313 | 4.410298083 | 1.03E-05 | 0.000320386 |
| 0.427989204 | -4.408617662 | 1.04E-05 | 0.000322636 |
| 0.177690646 | -4.407553828 | 1.05E-05 | 0.000323977 |
| 0.201805204 | -4.405798609 | 1.05E-05 | 0.000326363 |
| 0.13000523 | 4.404431206 | 1.06E-05 | 0.000328178 |
| 0.120297264 | -4.402671022 | 1.07E-05 | 0.000330601 |
| 0.369899009 | 4.39949407 | 1.09E-05 | 0.000335223 |
| 0.236725163 | 4.39756118 | 1.09E-05 | 0.000337965 |
| 0.054048093 | 4.39458524 | 1.11E-05 | 0.000342368 |
| 0.05054119 | 4.394194318 | 1.11E-05 | 0.000342599 |
| 0.159096133 | 4.394093408 | 1.11E-05 | 0.000342599 |
| 0.052567709 | 4.393944471 | 1.11E-05 | 0.000342599 |
| 0.114332849 | 4.388695874 | 1.14E-05 | 0.000350692 |
| 0.253748551 | 4.388408677 | 1.14E-05 | 0.000350692 |
| 0.92016666 | -4.388375437 | 1.14E-05 | 0.000350692 |
| 0.102619582 | -4.387681079 | 1.15E-05 | 0.000351548 |
| 0.734104634 | -4.387037528 | 1.15E-05 | 0.000352323 |
| 0.077346093 | 4.384584917 | 1.16E-05 | 0.000356047 |
| 0.280862267 | -4.383845639 | 1.17E-05 | 0.00035699 |
| 0.173207679 | 4.383016238 | 1.17E-05 | 0.000358082 |
| 0.24327593 | 4.38273012 | 1.17E-05 | 0.000358283 |
| 0.25344342 | -4.382553258 | 1.17E-05 | 0.000358305 |
| 0.210261103 | -4.381044955 | 1.18E-05 | 0.000360524 |
| 0.1042252 | -4.380474448 | 1.18E-05 | 0.000361198 |
| 0.282932894 | 4.380220025 | 1.19E-05 | 0.000361349 |
| 0.397793133 | 4.379568322 | 1.19E-05 | 0.00036216 |
| 0.286748193 | 4.379304496 | 1.19E-05 | 0.000362327 |
| 0.12446796 | -4.3784922 | 1.20E-05 | 0.000363408 |
| 0.63513753 | 4.378158785 | 1.20E-05 | 0.000363692 |
| 0.112495713 | -4.374401785 | 1.22E-05 | 0.000369736 |
| 0.106168569 | 4.373390591 | 1.22E-05 | 0.000371176 |
| 0.185036693 | -4.372841463 | 1.23E-05 | 0.000371834 |
| 0.168255259 | 4.372145222 | 1.23E-05 | 0.000372744 |
| 0.113582071 | 4.371696225 | 1.23E-05 | 0.000373233 |
| 0.175324052 | 4.37081952 | 1.24E-05 | 0.000374456 |
| 0.096336519 | -4.369782799 | 1.24E-05 | 0.000375959 |
| 0.114990214 | 4.369234301 | 1.25E-05 | 0.000376624 |
| 0.184511251 | -4.368585329 | 1.25E-05 | 0.000377464 |
| 0.111982713 | -4.368325198 | 1.25E-05 | 0.000377634 |
| 0.294830029 | -4.366214877 | 1.26E-05 | 0.000381016 |

| | | | |
|---|---|---|---|
| 0.162330173 | -4.364003024 | 1.28E-05 | 0.000384606 |
| 0.229824617 | -4.363830342 | 1.28E-05 | 0.000384625 |
| 0.547742726 | 4.360848583 | 1.30E-05 | 0.000389616 |
| 0.08075027 | 4.36051833 | 1.30E-05 | 0.000389819 |
| 0.197016494 | 4.36041146 | 1.30E-05 | 0.000389819 |
| 0.144627421 | 4.360164238 | 1.30E-05 | 0.000389971 |
| 0.071493592 | -4.359815328 | 1.30E-05 | 0.000390306 |
| 0.162605124 | 4.355772053 | 1.33E-05 | 0.000397288 |
| 0.29913066 | 4.354256469 | 1.34E-05 | 0.000399752 |
| 0.393295307 | 4.353387612 | 1.34E-05 | 0.000400897 |
| 0.262675059 | 4.35329812 | 1.34E-05 | 0.000400897 |
| 0.067422296 | 4.353146367 | 1.34E-05 | 0.000400897 |
| 0.12529538 | 4.349729878 | 1.36E-05 | 0.000406894 |
| 2.136810659 | -4.346531886 | 1.38E-05 | 0.000412567 |
| 0.120960567 | 4.34499636 | 1.39E-05 | 0.000415159 |
| 0.058719955 | 4.343750654 | 1.40E-05 | 0.000417215 |
| 0.095115788 | 4.343341561 | 1.40E-05 | 0.000417687 |
| 2.149220208 | -4.342485513 | 1.41E-05 | 0.000419012 |
| 0.20773006 | -4.338099524 | 1.44E-05 | 0.000427147 |
| 0.265293812 | 4.337887999 | 1.44E-05 | 0.000427246 |
| 0.194748099 | 4.337357119 | 1.44E-05 | 0.000427966 |
| 0.236431559 | 4.336929876 | 1.44E-05 | 0.000428486 |
| 0.125777062 | -4.335461655 | 1.45E-05 | 0.000431042 |
| 0.101091063 | 4.333961693 | 1.46E-05 | 0.000433674 |
| 0.14691571 | -4.333386 | 1.47E-05 | 0.000434494 |
| 0.096908531 | 4.332653484 | 1.47E-05 | 0.000435626 |
| 2.160687574 | -4.331819201 | 1.48E-05 | 0.000436962 |
| 0.175780162 | 4.330795753 | 1.49E-05 | 0.00043868 |
| 2.221273739 | 4.328612636 | 1.50E-05 | 0.000442728 |
| 0.094757483 | 4.326783227 | 1.51E-05 | 0.000446096 |
| 0.176410698 | 4.325402732 | 1.52E-05 | 0.000448574 |
| 0.097274427 | 4.324734259 | 1.53E-05 | 0.00044961 |
| 0.089606508 | 4.324135267 | 1.53E-05 | 0.000450507 |
| 0.25132769 | -4.323441814 | 1.54E-05 | 0.0004516 |
| 0.202518568 | 4.319482087 | 1.56E-05 | 0.00045917 |
| 0.552051428 | 4.319455511 | 1.56E-05 | 0.00045917 |
| 0.233407562 | -4.317289518 | 1.58E-05 | 0.000463363 |
| 0.142552918 | -4.315956829 | 1.59E-05 | 0.000465832 |
| 2.248436546 | 4.312751698 | 1.61E-05 | 0.000472298 |
| 0.124383924 | -4.312129043 | 1.62E-05 | 0.00047325 |
| 0.071325563 | 4.311988451 | 1.62E-05 | 0.00047325 |
| 0.209168714 | 4.308580007 | 1.64E-05 | 0.000480256 |
| 0.198416135 | -4.308362004 | 1.64E-05 | 0.000480384 |
| 0.296566328 | -4.30639374 | 1.66E-05 | 0.000484328 |
| 0.066201181 | 4.30581179 | 1.66E-05 | 0.000485223 |

| | | | |
|---|---|---|---|
| 0.178536407 | 4.305667801 | 1.66E-05 | 0.000485223 |
| 0.1799247 | -4.305246776 | 1.67E-05 | 0.000485798 |
| 0.185740537 | 4.303537689 | 1.68E-05 | 0.000489212 |
| 0.061388192 | -4.303276904 | 1.68E-05 | 0.000489438 |
| 0.088447763 | 4.297633022 | 1.73E-05 | 0.000501705 |
| 0.114024784 | -4.294771585 | 1.75E-05 | 0.000507857 |
| 0.202359112 | -4.294378959 | 1.75E-05 | 0.000508393 |
| 2.115461828 | 4.293822359 | 1.76E-05 | 0.000509307 |
| 0.588700178 | 4.291576899 | 1.77E-05 | 0.000514119 |
| 0.257752842 | -4.2907811 | 1.78E-05 | 0.000515597 |
| 0.078184348 | 4.286799449 | 1.81E-05 | 0.000524422 |
| 0.256450471 | -4.286694799 | 1.81E-05 | 0.000524422 |
| 0.131593001 | 4.284932423 | 1.83E-05 | 0.000528221 |
| 0.124249927 | 4.283800223 | 1.84E-05 | 0.00053054 |
| 0.27178055 | 4.279313008 | 1.87E-05 | 0.000540965 |
| 0.565434592 | -4.279007151 | 1.88E-05 | 0.000541325 |
| 0.082709817 | 4.278506124 | 1.88E-05 | 0.00054216 |
| 0.065051372 | -4.278146254 | 1.88E-05 | 0.000542652 |
| 0.446127545 | 4.277039994 | 1.89E-05 | 0.000544969 |
| 0.199979063 | -4.276357811 | 1.90E-05 | 0.000546254 |
| 0.101205849 | 4.275143669 | 1.91E-05 | 0.000548612 |
| 0.375134637 | 4.275083414 | 1.91E-05 | 0.000548612 |
| 0.400701447 | 4.274413402 | 1.92E-05 | 0.000549876 |
| 0.134226295 | 4.27050664 | 1.95E-05 | 0.000559204 |
| 0.188684735 | 4.270050141 | 1.95E-05 | 0.000559954 |
| 0.271352807 | -4.268037541 | 1.97E-05 | 0.000564631 |
| 0.121724125 | 4.267339875 | 1.98E-05 | 0.000566001 |
| 0.069700239 | 4.266959591 | 1.98E-05 | 0.000566567 |
| 0.094250883 | 4.266016405 | 1.99E-05 | 0.000568486 |
| 0.554419214 | -4.265874445 | 1.99E-05 | 0.000568486 |
| 0.095962243 | -4.265734435 | 1.99E-05 | 0.000568486 |
| 0.4665864 | -4.261693649 | 2.03E-05 | 0.00057846 |
| 0.225121383 | -4.260904914 | 2.04E-05 | 0.000579549 |
| 0.105573643 | 4.260895487 | 2.04E-05 | 0.000579549 |
| 0.110870105 | -4.260803557 | 2.04E-05 | 0.000579549 |
| 1.290513555 | -4.260271381 | 2.04E-05 | 0.000580525 |
| 0.360233807 | 4.254180654 | 2.10E-05 | 0.000596135 |
| 0.097630377 | 4.253692957 | 2.10E-05 | 0.000597018 |
| 0.202324739 | -4.253482788 | 2.10E-05 | 0.00059716 |
| 0.364748679 | 4.253327663 | 2.11E-05 | 0.00059716 |
| 0.1923772 | 4.250387208 | 2.13E-05 | 0.000604632 |
| 0.304583699 | 4.247138753 | 2.17E-05 | 0.000613035 |
| 0.123723397 | 4.245706603 | 2.18E-05 | 0.000616463 |
| 0.089187057 | -4.245576952 | 2.18E-05 | 0.000616463 |
| 0.453314695 | -4.244885104 | 2.19E-05 | 0.000617938 |

| | | | |
|---|---|---|---|
| 0.425289791 | -4.24450103 | 2.19E-05 | 0.000618351 |
| 0.139315446 | 4.244423897 | 2.19E-05 | 0.000618351 |
| 0.133265468 | 4.24364863 | 2.20E-05 | 0.000619772 |
| 0.26705429 | 4.24359784 | 2.20E-05 | 0.000619772 |
| 0.119024202 | 4.242710752 | 2.21E-05 | 0.000621797 |
| 0.158074903 | 4.241491042 | 2.22E-05 | 0.000624754 |
| 1.736721006 | 4.237370423 | 2.26E-05 | 0.000635887 |
| 0.703713655 | -4.235864367 | 2.28E-05 | 0.000639722 |
| 0.079592109 | 4.229930303 | 2.34E-05 | 0.000655984 |
| 0.338162339 | 4.229910263 | 2.34E-05 | 0.000655984 |
| 0.130787268 | 4.22897634 | 2.35E-05 | 0.000658259 |
| 0.087783952 | 4.226787677 | 2.37E-05 | 0.000664233 |
| 0.085298189 | 4.225185726 | 2.39E-05 | 0.000668516 |
| 0.251571219 | 4.222518409 | 2.42E-05 | 0.000676013 |
| 0.340103076 | 4.221868506 | 2.42E-05 | 0.000677499 |
| 0.137051113 | -4.221590111 | 2.43E-05 | 0.000677871 |
| 0.445923688 | 4.220440664 | 2.44E-05 | 0.000680869 |
| 0.167084679 | 4.220161909 | 2.44E-05 | 0.000681243 |
| 0.14914368 | -4.219007652 | 2.45E-05 | 0.00068427 |
| 0.146420837 | 4.218725147 | 2.46E-05 | 0.000684658 |
| 0.084880907 | 4.214433158 | 2.50E-05 | 0.00069733 |
| 0.245579257 | 4.214077479 | 2.51E-05 | 0.000697952 |
| 0.1627614 | 4.212830965 | 2.52E-05 | 0.000701336 |
| 2.201513954 | -4.211349727 | 2.54E-05 | 0.000705469 |
| 0.088866679 | 4.211002233 | 2.54E-05 | 0.000706072 |
| 0.386865765 | 4.209874515 | 2.56E-05 | 0.000709121 |
| 0.438424098 | -4.208545089 | 2.57E-05 | 0.000712819 |
| 0.076853111 | -4.207866693 | 2.58E-05 | 0.000714475 |
| 0.102787045 | 4.207482974 | 2.58E-05 | 0.000715201 |
| 0.129308599 | 4.207201125 | 2.59E-05 | 0.000715606 |
| 0.069878285 | 4.206120708 | 2.60E-05 | 0.000718544 |
| 0.181989211 | 4.205735058 | 2.60E-05 | 0.000719282 |
| 0.121792505 | 4.204710545 | 2.61E-05 | 0.000722057 |
| 2.139555676 | -4.204310313 | 2.62E-05 | 0.000722844 |
| 0.222446758 | 4.203832968 | 2.62E-05 | 0.00072388 |
| 0.154942977 | 4.20339877 | 2.63E-05 | 0.000724779 |
| 0.22589204 | -4.202792628 | 2.64E-05 | 0.000725932 |
| 0.098959578 | 4.202732213 | 2.64E-05 | 0.000725932 |
| 0.142227447 | 4.201342545 | 2.65E-05 | 0.000729909 |
| 0.22644054 | -4.200466934 | 2.66E-05 | 0.000732243 |
| 0.132555117 | 4.199067462 | 2.68E-05 | 0.000736285 |
| 0.135096185 | -4.196587766 | 2.71E-05 | 0.000743886 |
| 0.148467145 | 4.195441918 | 2.72E-05 | 0.000747153 |
| 2.12755058 | -4.195175574 | 2.73E-05 | 0.000747266 |
| 0.135213393 | 4.19510191 | 2.73E-05 | 0.000747266 |

| | | | |
|---|---|---|---|
| 0.099001114 | 4.1920673 | 2.76E-05 | 0.000756825 |
| 0.351258086 | 4.190128857 | 2.79E-05 | 0.000762806 |
| 0.065873635 | 4.188738014 | 2.81E-05 | 0.000766979 |
| 0.129061148 | 4.188459807 | 2.81E-05 | 0.000767403 |
| 0.174248994 | 4.187915011 | 2.82E-05 | 0.000768731 |
| 2.120099523 | 4.184034342 | 2.86E-05 | 0.000781454 |
| 2.130897461 | -4.183255415 | 2.87E-05 | 0.000783612 |
| 0.345618367 | -4.182283076 | 2.89E-05 | 0.000786444 |
| 2.157597375 | 4.181975399 | 2.89E-05 | 0.000786982 |
| 0.083224802 | 4.180227952 | 2.91E-05 | 0.000792524 |
| 0.133023012 | 4.178875937 | 2.93E-05 | 0.000796716 |
| 0.119087125 | 4.177030388 | 2.95E-05 | 0.000802668 |
| 0.103640667 | 4.173510934 | 3.00E-05 | 0.00081463 |
| 0.136989357 | -4.172229411 | 3.02E-05 | 0.00081868 |
| 2.176546521 | -4.171568215 | 3.03E-05 | 0.000820512 |
| 0.465019043 | -4.17022519 | 3.04E-05 | 0.000824812 |
| 0.090163479 | 4.169683444 | 3.05E-05 | 0.000825829 |
| 0.441007305 | -4.169640652 | 3.05E-05 | 0.000825829 |
| 0.15321369 | -4.168839051 | 3.06E-05 | 0.000828187 |
| 0.420842319 | 4.168458906 | 3.07E-05 | 0.000829018 |
| 0.21712462 | 4.166836691 | 3.09E-05 | 0.000834382 |
| 0.229210617 | 4.16645865 | 3.09E-05 | 0.000835211 |
| 0.141508062 | 4.164255976 | 3.12E-05 | 0.000842755 |
| 0.185559576 | -4.162729452 | 3.14E-05 | 0.000847848 |
| 0.066276071 | -4.162403444 | 3.15E-05 | 0.000848497 |
| 0.150498501 | -4.160618841 | 3.17E-05 | 0.000854589 |
| 0.057245622 | 4.15984017 | 3.18E-05 | 0.000855893 |
| 0.067093153 | 4.159797219 | 3.19E-05 | 0.000855893 |
| 0.152228244 | -4.159759981 | 3.19E-05 | 0.000855893 |
| 0.160710527 | -4.159666547 | 3.19E-05 | 0.000855893 |
| 0.510209249 | 4.156407204 | 3.23E-05 | 0.000867044 |
| 0.510209249 | 4.156407204 | 3.23E-05 | 0.000867044 |
| 0.377480032 | 4.15578644 | 3.24E-05 | 0.000868828 |
| 0.155598715 | 4.154541246 | 3.26E-05 | 0.000872997 |
| 0.121362849 | 4.152524484 | 3.29E-05 | 0.00088015 |
| 0.578261882 | 4.151962926 | 3.30E-05 | 0.000881521 |
| 0.149911318 | -4.151867338 | 3.30E-05 | 0.000881521 |
| 2.20232703 | 4.151695705 | 3.30E-05 | 0.000881602 |
| 0.159026633 | -4.151098803 | 3.31E-05 | 0.000883325 |
| 0.126367718 | -4.150116987 | 3.32E-05 | 0.00088654 |
| 2.142784876 | 4.149373909 | 3.33E-05 | 0.00088884 |
| 0.151539601 | -4.148666933 | 3.34E-05 | 0.000891004 |
| 0.158909196 | -4.147894166 | 3.36E-05 | 0.000893431 |
| 0.208032754 | -4.146346637 | 3.38E-05 | 0.000898818 |
| 0.097845735 | 4.146217496 | 3.38E-05 | 0.000898818 |

| | | | |
|---|---|---|---|
| 0.224929217 | -4.145097908 | 3.40E-05 | 0.00090263 |
| 0.072927577 | -4.144338179 | 3.41E-05 | 0.000905036 |
| 0.314563692 | 4.143788383 | 3.42E-05 | 0.000906618 |
| 0.071586021 | 4.143205391 | 3.42E-05 | 0.000908334 |
| 0.951084778 | -4.143011673 | 3.43E-05 | 0.000908509 |
| 0.16519333 | 4.141227483 | 3.45E-05 | 0.000915009 |
| 2.23113362 | -4.139085737 | 3.49E-05 | 0.000922991 |
| 0.34201133 | -4.138571045 | 3.49E-05 | 0.000924462 |
| 0.222777219 | 4.138236987 | 3.50E-05 | 0.000925207 |
| 2.157471949 | -4.135956151 | 3.53E-05 | 0.000933839 |
| 0.175120469 | 4.134075812 | 3.56E-05 | 0.000940905 |
| 0.264733211 | -4.132973699 | 3.58E-05 | 0.000944816 |
| 0.052918875 | 4.132567696 | 3.59E-05 | 0.000945873 |
| 0.380579455 | -4.130759718 | 3.62E-05 | 0.000952726 |
| 0.157095506 | 4.129997907 | 3.63E-05 | 0.00095527 |
| 0.135623585 | -4.126606515 | 3.68E-05 | 0.000968833 |
| 0.128512923 | -4.126315907 | 3.69E-05 | 0.00096943 |
| 0.155215028 | -4.125710352 | 3.70E-05 | 0.000971356 |
| 0.112850749 | 4.125225717 | 3.70E-05 | 0.000972775 |
| 0.090537776 | 4.125012946 | 3.71E-05 | 0.000973046 |
| 0.124569407 | -4.12420441 | 3.72E-05 | 0.00097584 |
| 0.271333299 | 4.124026206 | 3.72E-05 | 0.000975966 |
| 0.198414037 | -4.120729856 | 3.78E-05 | 0.000989399 |
| 2.185174819 | 4.118899748 | 3.81E-05 | 0.000996646 |
| 0.283962384 | 4.118289572 | 3.82E-05 | 0.000998645 |
| 0.190988037 | 4.118050426 | 3.82E-05 | 0.000999039 |
| 0.248871327 | -4.116734864 | 3.84E-05 | 0.001004111 |
| 0.135732122 | 4.115938159 | 3.86E-05 | 0.001006939 |
| 0.137181142 | -4.114939453 | 3.87E-05 | 0.001010659 |
| 0.46363861 | 4.114448306 | 3.88E-05 | 0.001012164 |
| 0.1352909 | 4.114152733 | 3.89E-05 | 0.001012575 |
| 0.07851564 | 4.114058885 | 3.89E-05 | 0.001012575 |
| 0.106689736 | 4.111415995 | 3.93E-05 | 0.001023582 |
| 2.188255097 | -4.110058239 | 3.96E-05 | 0.00102896 |
| 0.110308754 | 4.109038191 | 3.97E-05 | 0.001032855 |
| 0.309807116 | -4.107873478 | 3.99E-05 | 0.001037412 |
| 0.061491511 | 4.107485058 | 4.00E-05 | 0.001038494 |
| 2.179178777 | -4.107117355 | 4.01E-05 | 0.001039484 |
| 0.234603402 | -4.10607809 | 4.02E-05 | 0.001043504 |
| 0.080779706 | -4.105132309 | 4.04E-05 | 0.001047115 |
| 0.21585256 | -4.10245831 | 4.09E-05 | 0.001058537 |
| 0.156470504 | 4.102276143 | 4.09E-05 | 0.001058537 |
| 0.367364574 | 4.102181814 | 4.09E-05 | 0.001058537 |
| 0.088807444 | -4.100789006 | 4.12E-05 | 0.001064252 |
| 0.078080268 | 4.097646437 | 4.17E-05 | 0.001078114 |

| | | | |
|---|---|---|---|
| 0.239885036 | 4.095857447 | 4.21E-05 | 0.001085785 |
| 0.684620838 | 4.094517153 | 4.23E-05 | 0.001091392 |
| 0.111501884 | -4.094158263 | 4.24E-05 | 0.00109239 |
| 0.147562817 | -4.093471116 | 4.25E-05 | 0.001094845 |
| 0.385549935 | 4.093344282 | 4.25E-05 | 0.001094845 |
| 0.126588745 | 4.093141073 | 4.26E-05 | 0.001095112 |
| 0.055558453 | 4.090462321 | 4.31E-05 | 0.001107138 |
| 0.122268131 | -4.090215635 | 4.31E-05 | 0.001107615 |
| 0.077867929 | 4.089757772 | 4.32E-05 | 0.00110842 |
| 0.241760518 | 4.08975415 | 4.32E-05 | 0.00110842 |
| 0.474714093 | -4.089488428 | 4.32E-05 | 0.001108919 |
| 0.147537553 | -4.089357022 | 4.33E-05 | 0.001108919 |
| 0.340268073 | 4.088448167 | 4.34E-05 | 0.00111257 |
| 0.105004598 | 4.087709821 | 4.36E-05 | 0.001115413 |
| 0.280125347 | 4.087114921 | 4.37E-05 | 0.001117572 |
| 0.175875746 | -4.086572276 | 4.38E-05 | 0.001119484 |
| 0.122659492 | -4.085744147 | 4.39E-05 | 0.001122779 |
| 0.440136847 | 4.084981918 | 4.41E-05 | 0.001125413 |
| 0.522976144 | 4.084908245 | 4.41E-05 | 0.001125413 |
| 0.091884359 | -4.084476552 | 4.42E-05 | 0.0011268 |
| 0.184321784 | 4.083496612 | 4.44E-05 | 0.001130855 |
| 0.321924202 | 4.082987787 | 4.45E-05 | 0.001132625 |
| 0.067178343 | 4.082801923 | 4.45E-05 | 0.001132822 |
| 0.134911939 | 4.082395265 | 4.46E-05 | 0.001134096 |
| 0.110791775 | -4.081763786 | 4.47E-05 | 0.001136471 |
| 2.176361222 | 4.08061714 | 4.49E-05 | 0.001141379 |
| 0.226223747 | -4.079470113 | 4.51E-05 | 0.001146309 |
| 0.351767724 | -4.079058273 | 4.52E-05 | 0.001146366 |
| 0.351767724 | -4.079058273 | 4.52E-05 | 0.001146366 |
| 2.149620775 | 4.078915727 | 4.52E-05 | 0.001146366 |
| 2.156270533 | -4.07887828 | 4.53E-05 | 0.001146366 |
| 0.074732073 | 4.078711076 | 4.53E-05 | 0.001146476 |
| 2.205945437 | 4.076278555 | 4.58E-05 | 0.001157809 |
| 0.106669515 | 4.075068271 | 4.60E-05 | 0.001163123 |
| 0.142100157 | -4.074909335 | 4.60E-05 | 0.001163195 |
| 0.399300266 | 4.073595334 | 4.63E-05 | 0.001169054 |
| 0.13825916 | 4.073410667 | 4.63E-05 | 0.001169255 |
| 0.147465326 | -4.073046576 | 4.64E-05 | 0.001170359 |
| 0.060006299 | 4.07241091 | 4.65E-05 | 0.001172831 |
| 0.126992662 | -4.071883846 | 4.66E-05 | 0.00117476 |
| 0.50911962 | 4.06971486 | 4.71E-05 | 0.001185016 |
| 0.329381259 | 4.069306644 | 4.72E-05 | 0.00118636 |
| 0.129828458 | 4.065941672 | 4.78E-05 | 0.001202866 |
| 0.361000538 | -4.065700277 | 4.79E-05 | 0.001203367 |
| 0.086442878 | 4.06522863 | 4.80E-05 | 0.001205059 |

| | | | |
|---|---|---|---|
| 0.249759164 | 4.063875439 | 4.83E-05 | 0.001211322 |
| 0.120073394 | -4.061877869 | 4.87E-05 | 0.00122024 |
| 0.07939572 | 4.061876006 | 4.87E-05 | 0.00122024 |
| 0.098436392 | -4.061237524 | 4.88E-05 | 0.001222828 |
| 0.121670622 | -4.060975761 | 4.89E-05 | 0.001223446 |
| 0.14781853 | 4.060639625 | 4.89E-05 | 0.001224455 |
| 0.239608028 | -4.060259831 | 4.90E-05 | 0.001225695 |
| 0.272600694 | 4.059810884 | 4.91E-05 | 0.001227299 |
| 0.221782656 | -4.059606516 | 4.92E-05 | 0.001227619 |
| 2.204641264 | 4.058021689 | 4.95E-05 | 0.001235219 |
| 0.266566581 | 4.057174163 | 4.97E-05 | 0.001238948 |
| 0.145998728 | 4.055901388 | 4.99E-05 | 0.001244951 |
| 0.155414661 | -4.055327905 | 5.01E-05 | 0.001247244 |
| 0.111291747 | -4.054996145 | 5.01E-05 | 0.001248251 |
| 0.311865519 | 4.054506605 | 5.02E-05 | 0.001250102 |
| 2.163150199 | -4.054299672 | 5.03E-05 | 0.001250444 |
| 0.069023708 | 4.054064282 | 5.03E-05 | 0.001250867 |
| 0.063129823 | 4.053844124 | 5.04E-05 | 0.001250867 |
| 2.169373209 | 4.053792089 | 5.04E-05 | 0.001250867 |
| 0.102014624 | 4.053603335 | 5.04E-05 | 0.001251113 |
| 2.169989182 | -4.051895668 | 5.08E-05 | 0.001259513 |
| 0.124595186 | 4.050604496 | 5.11E-05 | 0.001265712 |
| 0.22234209 | 4.050221232 | 5.12E-05 | 0.001266929 |
| 2.176035874 | 4.050094636 | 5.12E-05 | 0.001266929 |
| 0.103736771 | 4.04993329 | 5.12E-05 | 0.001267032 |
| 0.290066824 | 4.049010436 | 5.14E-05 | 0.001271264 |
| 0.249440453 | 4.046456415 | 5.20E-05 | 0.001284427 |
| 0.401697003 | -4.046025942 | 5.21E-05 | 0.001285716 |
| 0.153618784 | 4.045937103 | 5.21E-05 | 0.001285716 |
| 0.237030621 | 4.045645008 | 5.22E-05 | 0.00128654 |
| 0.168822338 | 4.045225197 | 5.23E-05 | 0.001288066 |
| 2.177008488 | -4.04488617 | 5.23E-05 | 0.00128915 |
| 2.189515149 | 4.044609037 | 5.24E-05 | 0.001289895 |
| 0.440773399 | -4.044010104 | 5.25E-05 | 0.001292414 |
| 0.035356719 | -4.042513333 | 5.29E-05 | 0.001299497 |
| 0.239246033 | -4.042445837 | 5.29E-05 | 0.001299497 |
| 0.217983188 | -4.041910423 | 5.30E-05 | 0.001301682 |
| 0.239860625 | -4.041731993 | 5.31E-05 | 0.001301887 |
| 0.220989493 | -4.041053133 | 5.32E-05 | 0.001303562 |
| 0.445779413 | -4.04104565 | 5.32E-05 | 0.001303562 |
| 0.450834136 | -4.041006396 | 5.32E-05 | 0.001303562 |
| 0.816888726 | 4.040340542 | 5.34E-05 | 0.001306481 |
| 0.091311732 | -4.039831038 | 5.35E-05 | 0.001308535 |
| 0.170025772 | -4.03914253 | 5.36E-05 | 0.001311592 |
| 0.132175691 | 4.038338714 | 5.38E-05 | 0.001315303 |

| | | | |
| --- | --- | --- | --- |
| 0.162653067 | -4.037560271 | 5.40E-05 | 0.001318881 |
| 0.065646307 | -4.036909865 | 5.42E-05 | 0.001321748 |
| 2.273711827 | 4.034610229 | 5.47E-05 | 0.001333958 |
| 0.073452757 | 4.034090238 | 5.48E-05 | 0.001336114 |
| 0.396214324 | -4.03315254 | 5.50E-05 | 0.001340655 |
| 0.146912653 | -4.032628193 | 5.52E-05 | 0.001342846 |
| 0.14801233 | -4.029261238 | 5.60E-05 | 0.001361408 |
| 0.056986218 | -4.025199589 | 5.69E-05 | 0.001384293 |
| 0.778101197 | 4.024967525 | 5.70E-05 | 0.001384831 |
| 2.208485001 | -4.02374077 | 5.73E-05 | 0.001391236 |
| 0.412344317 | 4.021072186 | 5.79E-05 | 0.001406253 |
| 0.388455115 | 4.020526606 | 5.81E-05 | 0.001408218 |
| 2.170423378 | -4.020368394 | 5.81E-05 | 0.001408218 |
| 0.27919617 | -4.020321738 | 5.81E-05 | 0.001408218 |
| 0.18718644 | -4.019439697 | 5.83E-05 | 0.001412659 |
| 0.091621582 | -4.018523515 | 5.86E-05 | 0.001416696 |
| 0.134467075 | 4.018486628 | 5.86E-05 | 0.001416696 |
| 0.141091967 | 4.017960447 | 5.87E-05 | 0.00141865 |
| 0.110614559 | -4.017881649 | 5.87E-05 | 0.00141865 |
| 0.070328443 | -4.017662792 | 5.88E-05 | 0.001418972 |
| 0.275960594 | -4.0175481 | 5.88E-05 | 0.001418972 |
| 0.260831771 | 4.017058398 | 5.89E-05 | 0.00142108 |
| 0.316444399 | 4.014280583 | 5.96E-05 | 0.001437066 |
| 0.588498613 | 4.013975661 | 5.97E-05 | 0.001438072 |
| 0.196440722 | 4.011378733 | 6.04E-05 | 0.001453125 |
| 2.194775307 | 4.010999948 | 6.05E-05 | 0.001454597 |
| 0.098542895 | 4.008717935 | 6.10E-05 | 0.001467486 |
| 0.356059602 | 4.008578901 | 6.11E-05 | 0.001467486 |
| 2.155004659 | -4.008452283 | 6.11E-05 | 0.001467486 |
| 0.142921835 | -4.008358473 | 6.11E-05 | 0.001467486 |
| 0.499463293 | 4.008158785 | 6.12E-05 | 0.001467861 |
| 0.115161886 | 4.004099683 | 6.23E-05 | 0.00149241 |
| 0.090022921 | 4.000715519 | 6.32E-05 | 0.001512453 |
| 2.177941832 | -4.000665647 | 6.32E-05 | 0.001512453 |
| 2.181076607 | -3.999791093 | 6.34E-05 | 0.001517159 |
| 0.183444495 | -3.998650499 | 6.37E-05 | 0.001523591 |
| 0.080756753 | -3.998205848 | 6.38E-05 | 0.001525558 |
| 0.343171552 | -3.997386381 | 6.40E-05 | 0.001529602 |
| 0.298833252 | -3.997300761 | 6.41E-05 | 0.001529602 |
| 0.122486539 | -3.996434997 | 6.43E-05 | 0.001534134 |
| 0.12208441 | -3.996322256 | 6.43E-05 | 0.001534134 |
| 0.177855971 | 3.996118241 | 6.44E-05 | 0.001534555 |
| 0.133546875 | -3.994974916 | 6.47E-05 | 0.001541076 |
| 0.138226458 | 3.994711629 | 6.48E-05 | 0.001541887 |
| 0.109114201 | -3.993913053 | 6.50E-05 | 0.001546186 |

| | | | |
|---|---|---|---|
| 2.212182995 | -3.993609761 | 6.51E-05 | 0.001547261 |
| 0.378062957 | -3.993219976 | 6.52E-05 | 0.001548902 |
| 0.363088762 | -3.993013337 | 6.52E-05 | 0.001549348 |
| 0.3415583 | -3.99248662 | 6.54E-05 | 0.001551888 |
| 0.439465125 | 3.992298421 | 6.54E-05 | 0.001552214 |
| 0.168751051 | 3.991483608 | 6.57E-05 | 0.001556473 |
| 1.043732542 | 3.991372286 | 6.57E-05 | 0.001556473 |
| 0.191343842 | -3.991101166 | 6.58E-05 | 0.001557346 |
| 0.524982865 | -3.990591006 | 6.59E-05 | 0.001559792 |
| 0.07927036 | 3.990376471 | 6.60E-05 | 0.001560295 |
| 0.075196799 | 3.988759874 | 6.64E-05 | 0.001570052 |
| 0.11857009 | 3.988011895 | 6.66E-05 | 0.001573859 |
| 0.115973335 | -3.98790948 | 6.67E-05 | 0.001573859 |
| 2.19999667 | 3.987530001 | 6.68E-05 | 0.001575462 |
| 0.161639652 | 3.985244201 | 6.74E-05 | 0.001589784 |
| 0.388502766 | 3.98389737 | 6.78E-05 | 0.001597055 |
| 0.082416134 | 3.983885066 | 6.78E-05 | 0.001597055 |
| 2.206134394 | -3.983006825 | 6.80E-05 | 0.001602043 |
| 0.12608897 | -3.982656105 | 6.81E-05 | 0.001603481 |
| 2.213318408 | 3.980583918 | 6.87E-05 | 0.001616589 |
| 0.288337005 | 3.979350316 | 6.91E-05 | 0.00162406 |
| 0.415354811 | 3.978280216 | 6.94E-05 | 0.001630443 |
| 0.10444158 | 3.976941922 | 6.98E-05 | 0.001638696 |
| 2.173692526 | 3.975430596 | 7.03E-05 | 0.001647424 |
| 0.446065214 | 3.975403463 | 7.03E-05 | 0.001647424 |
| 2.169264582 | -3.97513861 | 7.03E-05 | 0.001648308 |
| 0.059863855 | 3.974692193 | 7.05E-05 | 0.001650327 |
| 0.091065275 | 3.974572962 | 7.05E-05 | 0.001650327 |
| 0.065037164 | 3.974325958 | 7.06E-05 | 0.001650895 |
| 0.098258301 | -3.974217239 | 7.06E-05 | 0.001650895 |
| 0.385768922 | -3.97382995 | 7.07E-05 | 0.001652632 |
| 0.167140853 | 3.97347093 | 7.08E-05 | 0.001654176 |
| 0.172705131 | -3.97329132 | 7.09E-05 | 0.001654474 |
| 0.168164479 | -3.970207466 | 7.18E-05 | 0.001675074 |
| 0.118901822 | 3.968973132 | 7.22E-05 | 0.001681939 |
| 0.128535803 | -3.96895963 | 7.22E-05 | 0.001681939 |
| 0.194744954 | 3.968689213 | 7.23E-05 | 0.001682317 |
| 0.109597148 | 3.968633091 | 7.23E-05 | 0.001682317 |
| 0.156174739 | -3.968193971 | 7.24E-05 | 0.001684455 |
| 0.256190683 | -3.967605168 | 7.26E-05 | 0.001687655 |
| 0.377436008 | 3.967210877 | 7.27E-05 | 0.001689483 |
| 0.244953413 | -3.96445313 | 7.36E-05 | 0.001708156 |
| 0.10695623 | -3.964225965 | 7.36E-05 | 0.001708807 |
| 0.175883284 | -3.963858921 | 7.37E-05 | 0.001710462 |
| 0.142837025 | 3.963274597 | 7.39E-05 | 0.001713678 |

| | | | |
|---|---|---|---|
| 0.088284819 | 3.96271212 | 7.41E-05 | 0.001716743 |
| 0.417324657 | 3.962075317 | 7.43E-05 | 0.00172035 |
| 2.151318114 | 3.961310303 | 7.45E-05 | 0.001724041 |
| 0.207867528 | 3.961291929 | 7.45E-05 | 0.001724041 |
| 0.165446788 | -3.960818899 | 7.47E-05 | 0.001726478 |
| 0.179300278 | -3.959740266 | 7.50E-05 | 0.001733309 |
| 0.221128031 | 3.957865571 | 7.56E-05 | 0.001744945 |
| 0.14389976 | 3.957843497 | 7.56E-05 | 0.001744945 |
| 0.271141813 | -3.957735121 | 7.57E-05 | 0.001744945 |
| 0.169006977 | 3.957013042 | 7.59E-05 | 0.001749234 |
| 0.067158216 | 3.956504928 | 7.61E-05 | 0.001751964 |
| 0.322003202 | -3.955805395 | 7.63E-05 | 0.001756104 |
| 0.231108881 | -3.954176865 | 7.68E-05 | 0.001767106 |
| 2.198610752 | -3.953551617 | 7.70E-05 | 0.00177073 |
| 0.312716217 | 3.951822467 | 7.76E-05 | 0.001782569 |
| 0.206895689 | 3.951632291 | 7.76E-05 | 0.001782978 |
| 0.565855245 | 3.950399315 | 7.80E-05 | 0.001791177 |
| 0.072577452 | -3.9486074 | 7.86E-05 | 0.001803617 |
| 0.134569871 | -3.94714725 | 7.91E-05 | 0.001813625 |
| 2.223984186 | 3.946712842 | 7.92E-05 | 0.001815893 |
| 0.439800588 | -3.946408855 | 7.93E-05 | 0.001817174 |
| 0.217135478 | 3.94600602 | 7.95E-05 | 0.001819208 |
| 0.149439511 | -3.944836336 | 7.99E-05 | 0.001827082 |
| 2.21504236 | -3.94287724 | 8.05E-05 | 0.001841041 |
| 2.17786144 | -3.941273599 | 8.11E-05 | 0.001852353 |
| 0.166118021 | -3.940783644 | 8.12E-05 | 0.001855098 |
| 0.258743068 | -3.940122844 | 8.14E-05 | 0.001859171 |
| 0.098783593 | -3.939983738 | 8.15E-05 | 0.001859205 |
| 0.212062354 | -3.939742354 | 8.16E-05 | 0.001860033 |
| 0.076307153 | 3.939382303 | 8.17E-05 | 0.001861782 |
| 0.163734969 | 3.939044681 | 8.18E-05 | 0.001862862 |
| 0.475347993 | 3.938974373 | 8.18E-05 | 0.001862862 |
| 0.250971266 | 3.937560739 | 8.23E-05 | 0.001872819 |
| 0.082642857 | -3.936252891 | 8.28E-05 | 0.001881996 |
| 0.158213379 | 3.933798521 | 8.36E-05 | 0.001900264 |
| 0.067586121 | 3.933085477 | 8.39E-05 | 0.001904848 |
| 0.127728229 | 3.932907332 | 8.39E-05 | 0.001905196 |
| 0.16644696 | 3.932394942 | 8.41E-05 | 0.001908197 |
| 0.07872542 | 3.930804758 | 8.47E-05 | 0.001919792 |
| 0.171560954 | -3.929308708 | 8.52E-05 | 0.001930248 |
| 0.43980652 | -3.929230749 | 8.52E-05 | 0.001930248 |
| 0.093000323 | 3.927982252 | 8.57E-05 | 0.001939213 |
| 2.162189581 | 3.927677464 | 8.58E-05 | 0.001940591 |
| 0.251446097 | -3.927149682 | 8.60E-05 | 0.001943771 |
| 0.108733564 | 3.927008898 | 8.60E-05 | 0.001943828 |

| | | | |
|---|---|---|---|
| 0.304996705 | 3.925321847 | 8.66E-05 | 0.001956414 |
| 0.155558284 | 3.925037256 | 8.67E-05 | 0.001957641 |
| 0.273601995 | -3.923700043 | 8.72E-05 | 0.001967245 |
| 0.222055053 | 3.923591862 | 8.72E-05 | 0.001967245 |
| 0.346414269 | 3.923298415 | 8.73E-05 | 0.001968552 |
| 0.197545121 | 3.922966801 | 8.75E-05 | 0.001969651 |
| 0.352919946 | 3.922897142 | 8.75E-05 | 0.001969651 |
| 0.200136665 | -3.921601553 | 8.80E-05 | 0.001979177 |
| 0.160624156 | -3.91921869 | 8.88E-05 | 0.00199774 |
| 2.202111974 | 3.91782188 | 8.94E-05 | 0.002008238 |
| 0.075759022 | 3.916919418 | 8.97E-05 | 0.002014654 |
| 0.099803596 | -3.915992116 | 9.00E-05 | 0.002021297 |
| 0.084205036 | 3.914234616 | 9.07E-05 | 0.002034326 |
| 0.09886038 | 3.914175683 | 9.07E-05 | 0.002034326 |
| 0.123142043 | 3.913364698 | 9.10E-05 | 0.002040048 |
| 1.387449842 | -3.912999439 | 9.12E-05 | 0.002042012 |
| 0.323488257 | 3.91203636 | 9.15E-05 | 0.002049045 |
| 0.128021527 | -3.911210674 | 9.18E-05 | 0.002054932 |
| 0.081601395 | 3.910464189 | 9.21E-05 | 0.00206016 |
| 0.099722034 | -3.909877428 | 9.23E-05 | 0.002064035 |
| 0.24183518 | 3.909549104 | 9.25E-05 | 0.002065707 |
| 2.194856776 | -3.909364832 | 9.25E-05 | 0.00206571 |
| 0.104903636 | 3.909273245 | 9.26E-05 | 0.00206571 |
| 0.934735656 | 3.90915089 | 9.26E-05 | 0.00206571 |
| 0.161458463 | 3.908124922 | 9.30E-05 | 0.002073362 |
| 0.590853716 | 3.907936635 | 9.31E-05 | 0.002073841 |
| 0.080884918 | 3.907634572 | 9.32E-05 | 0.002075298 |
| 2.257997716 | -3.907057588 | 9.34E-05 | 0.002079119 |
| 0.251278298 | -3.906772693 | 9.35E-05 | 0.002080432 |
| 2.232687015 | -3.904806456 | 9.43E-05 | 0.002096273 |
| 2.155169838 | 3.902436117 | 9.52E-05 | 0.002114986 |
| 1.178244157 | 3.902392168 | 9.52E-05 | 0.002114986 |
| 0.162092461 | -3.901431865 | 9.56E-05 | 0.002122057 |
| 0.125498517 | -3.901320204 | 9.57E-05 | 0.002122057 |
| 0.104103714 | 3.901153811 | 9.57E-05 | 0.002122359 |
| 2.182624413 | 3.898717017 | 9.67E-05 | 0.002142659 |
| 0.633405501 | 3.897039695 | 9.74E-05 | 0.002156372 |
| 0.372644889 | -3.892805487 | 9.91E-05 | 0.002193177 |
| 0.434699069 | 3.89108647 | 9.98E-05 | 0.002207574 |
| 0.083136088 | 3.889879936 | 0.000100294 | 0.002217372 |
| 0.60394577 | 3.888600475 | 0.000100824 | 0.00222788 |
| 0.510019851 | 3.888199188 | 0.000100991 | 0.002230354 |
| 2.269343584 | 3.887782694 | 0.000101164 | 0.00223297 |
| 0.509555079 | -3.886557955 | 0.000101676 | 0.002243043 |
| 0.225784055 | -3.886223546 | 0.000101816 | 0.002244916 |

| | | | |
| --- | --- | --- | --- |
| 0.206204666 | -3.885525094 | 0.000102109 | 0.00225016 |
| 0.30205733 | 3.882416391 | 0.000103424 | 0.002277896 |
| 0.101973965 | 3.880817327 | 0.000104106 | 0.002291685 |
| 0.176591809 | -3.878297206 | 0.00010519 | 0.002314297 |
| 0.097066958 | 3.878007967 | 0.000105315 | 0.002314568 |
| 0.198768208 | -3.877818308 | 0.000105397 | 0.002314568 |
| 0.091441935 | 3.87780773 | 0.000105402 | 0.002314568 |
| 0.093880223 | 3.877742647 | 0.00010543 | 0.002314568 |
| 0.098822884 | 3.873249257 | 0.000107394 | 0.002356406 |
| 0.181086183 | -3.872552708 | 0.000107701 | 0.002361878 |
| 0.185608749 | 3.872106723 | 0.000107899 | 0.00236493 |
| 0.298814226 | -3.870562546 | 0.000108584 | 0.002377902 |
| 0.084355979 | 3.870510922 | 0.000108607 | 0.002377902 |
| 0.25745238 | -3.870302243 | 0.000108701 | 0.002378657 |
| 2.250239787 | -3.869727922 | 0.000108957 | 0.002382985 |
| 0.065166716 | -3.869003369 | 0.000109281 | 0.002388792 |
| 0.288314838 | -3.868285929 | 0.000109603 | 0.002394136 |
| 0.112588941 | 3.868196324 | 0.000109643 | 0.002394136 |
| 0.496212913 | 3.868056414 | 0.000109706 | 0.002394223 |
| 0.878544948 | 3.867204775 | 0.00011009 | 0.002400402 |
| 0.913173262 | 3.867118354 | 0.000110129 | 0.002400402 |
| 0.49961966 | -3.866954328 | 0.000110203 | 0.002400402 |
| 0.201297477 | 3.86683386 | 0.000110257 | 0.002400402 |
| 0.097239788 | -3.866773938 | 0.000110285 | 0.002400402 |
| 0.235339119 | -3.866110057 | 0.000110585 | 0.00240441 |
| 0.312669389 | 3.866073107 | 0.000110602 | 0.00240441 |
| 0.250601413 | -3.865975292 | 0.000110646 | 0.00240441 |
| 0.13495466 | 3.865561143 | 0.000110834 | 0.002407207 |
| 0.292942651 | -3.865078255 | 0.000111054 | 0.00240977 |
| 0.857719304 | 3.865040823 | 0.000111071 | 0.00240977 |
| 0.464776297 | -3.864723285 | 0.000111215 | 0.00241162 |
| 0.188016851 | 3.864530367 | 0.000111303 | 0.002411974 |
| 0.214622162 | 3.864427273 | 0.00011135 | 0.002411974 |
| 0.18192074 | -3.863743759 | 0.000111662 | 0.002417448 |
| 0.148594314 | -3.863402363 | 0.000111819 | 0.002419543 |
| 0.171440055 | -3.862852211 | 0.000112071 | 0.00242371 |
| 2.169617658 | 3.862290997 | 0.000112329 | 0.002427995 |
| 0.071362821 | -3.860682887 | 0.000113071 | 0.002442733 |
| 0.168101287 | 3.857587337 | 0.000114512 | 0.002472554 |
| 0.462149171 | 3.857288387 | 0.000114652 | 0.002474265 |
| 0.197203694 | -3.856218628 | 0.000115155 | 0.002483794 |
| 0.231606367 | 3.853854337 | 0.000116273 | 0.002506585 |
| 0.283725672 | 3.853575229 | 0.000116405 | 0.002508115 |
| 0.071898682 | 3.85328501 | 0.000116544 | 0.002509761 |
| 0.23074204 | 3.85299573 | 0.000116681 | 0.002511399 |

| | | | |
|---|---|---|---|
| 0.064202841 | 3.852419236 | 0.000116957 | 0.002515989 |
| 1.080265657 | 3.851439198 | 0.000117426 | 0.002524745 |
| 2.952062229 | 3.85105522 | 0.00011761 | 0.002527371 |
| 0.27420435 | -3.849769181 | 0.000118229 | 0.002539336 |
| 0.090857672 | 3.849166818 | 0.00011852 | 0.002544244 |
| 0.169634855 | 3.848284424 | 0.000118948 | 0.002552076 |
| 0.136380912 | 3.84520569 | 0.000120451 | 0.00258297 |
| 0.424838991 | 3.843995914 | 0.000121047 | 0.002594375 |
| 2.171696122 | 3.842939836 | 0.000121569 | 0.002604196 |
| 0.660644762 | 3.84257296 | 0.000121751 | 0.00260672 |
| 0.313658858 | 3.842311704 | 0.000121881 | 0.002608123 |
| 0.323224719 | 3.840968019 | 0.00012255 | 0.002621063 |
| 0.230059806 | -3.839024226 | 0.000123524 | 0.002640509 |
| 0.239150769 | 3.836623076 | 0.000124738 | 0.002665047 |
| 0.446787412 | 3.835983757 | 0.000125063 | 0.002670071 |
| 0.154764796 | -3.8359022 | 0.000125104 | 0.002670071 |
| 0.188138003 | -3.83569672 | 0.000125209 | 0.002670259 |
| 0.147777755 | -3.835627043 | 0.000125244 | 0.002670259 |
| 0.244516061 | 3.834966796 | 0.000125581 | 0.002676039 |
| 0.173367541 | -3.833823995 | 0.000126166 | 0.002686349 |
| 0.342067227 | 3.833764035 | 0.000126197 | 0.002686349 |
| 2.188317349 | 3.832440103 | 0.000126878 | 0.002699284 |
| 2.178423973 | 3.832325454 | 0.000126938 | 0.002699284 |
| 0.080519008 | -3.831241092 | 0.000127498 | 0.002709793 |
| 0.135123539 | 3.830879638 | 0.000127686 | 0.002711316 |
| 0.083181732 | 3.830845819 | 0.000127704 | 0.002711316 |
| 0.287016799 | -3.828953104 | 0.00012869 | 0.002730226 |
| 0.219202097 | 3.828878529 | 0.000128729 | 0.002730226 |
| 0.103500897 | -3.827608708 | 0.000129394 | 0.002742915 |
| 0.173284112 | 3.82684271 | 0.000129797 | 0.002750027 |
| 0.05573427 | -3.826213231 | 0.00013013 | 0.002753823 |
| 0.332245669 | -3.826118768 | 0.00013018 | 0.002753823 |
| 0.284373146 | 3.826118288 | 0.00013018 | 0.002753823 |
| 0.352472506 | 3.825238033 | 0.000130646 | 0.002762245 |
| 0.872655022 | 3.825107921 | 0.000130715 | 0.002762268 |
| 0.099013254 | -3.824655971 | 0.000130955 | 0.002765902 |
| 0.085086836 | -3.824268135 | 0.000131161 | 0.002767558 |
| 2.265793216 | 3.824252598 | 0.000131169 | 0.002767558 |
| 0.104963985 | 3.821087318 | 0.000132865 | 0.002801872 |
| 0.062190283 | 3.820599703 | 0.000133128 | 0.002805962 |
| 0.069469558 | -3.819389906 | 0.000133782 | 0.002818298 |
| 0.178648576 | -3.819241851 | 0.000133862 | 0.002818529 |
| 0.41433191 | 3.818280721 | 0.000134385 | 0.002826706 |
| 0.115095151 | -3.818260739 | 0.000134396 | 0.002826706 |
| 0.120261975 | 3.817997424 | 0.000134539 | 0.002826706 |

| | | | |
|---|---|---|---|
| 0.180691007 | 3.817846215 | 0.000134622 | 0.002826706 |
| 2.199041655 | 3.817788666 | 0.000134653 | 0.002826706 |
| 0.323040501 | -3.817755889 | 0.000134671 | 0.002826706 |
| 0.166969454 | 3.817634257 | 0.000134737 | 0.002826706 |
| 2.208327042 | -3.816123456 | 0.000135565 | 0.002841271 |
| 0.198696761 | 3.816111104 | 0.000135571 | 0.002841271 |
| 0.293783416 | -3.815510543 | 0.000135902 | 0.002846106 |
| 0.079899501 | 3.815436883 | 0.000135942 | 0.002846106 |
| 0.121646682 | 3.815241354 | 0.00013605 | 0.002846895 |
| 0.112032229 | -3.814042896 | 0.000136712 | 0.002859272 |
| 0.398337678 | 3.812575083 | 0.000137526 | 0.002874833 |
| 0.152177794 | 3.812067914 | 0.000137809 | 0.002878885 |
| 2.188420432 | 3.81197308 | 0.000137862 | 0.002878885 |
| 0.276238698 | -3.81114846 | 0.000138323 | 0.002887024 |
| 2.201963542 | 3.810702722 | 0.000138572 | 0.002890751 |
| 0.175117048 | 3.810524327 | 0.000138672 | 0.002891354 |
| 0.079010711 | -3.809722546 | 0.000139123 | 0.00289926 |
| 0.252514165 | -3.809524541 | 0.000139234 | 0.002900096 |
| 0.10738266 | 3.808878216 | 0.000139599 | 0.002906197 |
| 0.103178707 | -3.806733163 | 0.000140815 | 0.002928753 |
| 0.630012372 | 3.806712658 | 0.000140826 | 0.002928753 |
| 0.295796819 | 3.806271417 | 0.000141078 | 0.00293248 |
| 0.129820337 | -3.805869557 | 0.000141307 | 0.002934426 |
| 0.065720067 | 3.805854383 | 0.000141316 | 0.002934426 |
| 0.210558565 | 3.805550863 | 0.000141489 | 0.002936527 |
| 0.089889031 | -3.804414077 | 0.00014214 | 0.00294854 |
| 0.214457017 | -3.803138351 | 0.000142875 | 0.00296226 |
| 0.227545648 | -3.80247266 | 0.000143259 | 0.00296872 |
| 0.354261966 | 3.801426955 | 0.000143865 | 0.00297976 |
| 2.214153519 | -3.801130046 | 0.000144038 | 0.002981815 |
| 0.141077944 | 3.800151445 | 0.000144608 | 0.002992091 |
| 0.134544428 | -3.799527949 | 0.000144972 | 0.002998103 |
| 0.067127311 | 3.798537245 | 0.000145553 | 0.00300858 |
| 0.69898008 | 3.798106867 | 0.000145805 | 0.00301079 |
| 0.203189978 | -3.798103205 | 0.000145808 | 0.00301079 |
| 0.573127486 | 3.797193831 | 0.000146343 | 0.003018855 |
| 0.127104882 | 3.797188224 | 0.000146347 | 0.003018855 |
| 0.120687337 | 3.796648637 | 0.000146665 | 0.003023896 |
| 0.464409343 | 3.79614001 | 0.000146967 | 0.003028568 |
| 0.117684537 | 3.794060758 | 0.000148203 | 0.003052509 |
| 0.262154536 | 3.793911088 | 0.000148293 | 0.003052804 |
| 0.339584329 | -3.792853656 | 0.000148926 | 0.003064287 |
| 0.109445583 | 3.792023827 | 0.000149425 | 0.003072992 |
| 0.191206457 | -3.791698262 | 0.000149621 | 0.003075468 |
| 0.176714147 | -3.791205405 | 0.000149918 | 0.003080021 |

| | | | |
|---|---|---|---|
| 2.251198098 | -3.790336768 | 0.000150443 | 0.003089252 |
| 0.390645342 | 3.789634317 | 0.000150869 | 0.003096436 |
| 0.236679701 | 3.788747625 | 0.000151409 | 0.003105939 |
| 2.302549144 | -3.787995823 | 0.000151867 | 0.00311378 |
| 0.533222842 | -3.787218336 | 0.000152343 | 0.003121961 |
| 0.249509928 | 3.786355062 | 0.000152873 | 0.003131244 |
| 0.427706119 | 3.786061697 | 0.000153054 | 0.003133362 |
| 0.173127891 | -3.785833448 | 0.000153194 | 0.003134661 |
| 1.009769554 | 3.784998289 | 0.00015371 | 0.003143625 |
| 0.504739264 | 3.78400546 | 0.000154324 | 0.003154612 |
| 0.741333481 | 3.783684402 | 0.000154524 | 0.003157099 |
| 0.119463348 | -3.783228392 | 0.000154807 | 0.003161302 |
| 0.384373749 | -3.782768302 | 0.000155094 | 0.003165564 |
| 0.221202218 | 3.782217304 | 0.000155438 | 0.003169949 |
| 0.201846643 | -3.782174126 | 0.000155465 | 0.003169949 |
| 0.285210797 | 3.7819146 | 0.000155627 | 0.003171666 |
| 0.221559225 | 3.779183288 | 0.000157344 | 0.003205048 |
| 0.26448302 | -3.778206905 | 0.000157962 | 0.003216026 |
| 0.184848314 | -3.777936699 | 0.000158133 | 0.003217905 |
| 2.237456334 | 3.777424679 | 0.000158458 | 0.003222912 |
| 0.052941883 | 3.776948344 | 0.000158762 | 0.003227465 |
| 0.145416505 | -3.775836355 | 0.000159472 | 0.003240279 |
| 2.251820908 | -3.775435614 | 0.000159728 | 0.003243872 |
| 0.113886424 | -3.774700638 | 0.0001602 | 0.003251827 |
| 0.140146419 | -3.773252194 | 0.000161133 | 0.00326914 |
| 0.192905474 | -3.770486532 | 0.00016293 | 0.003303936 |
| 0.107577757 | 3.770270128 | 0.000163071 | 0.003305154 |
| 1.376692295 | -3.769895327 | 0.000163316 | 0.003308472 |
| 0.163653113 | 3.768986098 | 0.000163912 | 0.003318892 |
| 2.254933515 | -3.768363376 | 0.000164321 | 0.003325525 |
| 0.153397455 | -3.767067773 | 0.000165176 | 0.003341161 |
| 0.404105311 | 3.766742004 | 0.000165392 | 0.003343858 |
| 0.218054656 | -3.765702654 | 0.000166081 | 0.003356131 |
| 0.096407379 | 3.764806638 | 0.000166678 | 0.003366515 |
| 0.1079665 | -3.762661998 | 0.000168114 | 0.00339384 |
| 0.127451107 | -3.762183453 | 0.000168436 | 0.003398193 |
| 0.1320287 | -3.762093327 | 0.000168497 | 0.003398193 |
| 0.942747465 | 3.761187961 | 0.000169108 | 0.003408827 |
| 0.145762824 | 3.760813019 | 0.000169362 | 0.00341225 |
| 0.396257746 | 3.759885375 | 0.000169991 | 0.003423231 |
| 0.488508564 | 3.758117199 | 0.000171197 | 0.003445439 |
| 0.119896393 | 3.758019492 | 0.000171264 | 0.003445439 |
| 0.247835283 | 3.757630157 | 0.00017153 | 0.003449096 |
| 0.052229526 | 3.757482531 | 0.000171631 | 0.003449306 |
| 0.077014619 | 3.757367465 | 0.00017171 | 0.003449306 |

| | | | |
|---|---|---|---|
| 0.179381918 | -3.756953204 | 0.000171995 | 0.003453313 |
| 0.187053128 | 3.756607919 | 0.000172232 | 0.003456372 |
| 0.2521508 | 3.755795248 | 0.000172792 | 0.003465897 |
| 0.228547943 | -3.754154173 | 0.000173928 | 0.003486961 |
| 0.176161763 | -3.753575659 | 0.00017433 | 0.003493299 |
| 0.589312778 | 3.753214594 | 0.000174581 | 0.003495546 |
| 0.08932627 | 3.7531677 | 0.000174614 | 0.003495546 |
| 0.325841526 | 3.752786665 | 0.00017488 | 0.003499143 |
| 0.110562194 | -3.752292289 | 0.000175225 | 0.003503027 |
| 0.075736362 | 3.752162219 | 0.000175316 | 0.003503027 |
| 0.188148762 | -3.752138866 | 0.000175332 | 0.003503027 |
| 0.107524512 | 3.751767302 | 0.000175592 | 0.003506501 |
| 0.167522737 | 3.751575613 | 0.000175727 | 0.003507461 |
| 0.278164128 | -3.75052817 | 0.000176462 | 0.003520418 |
| 2.302347548 | 3.749662007 | 0.000177073 | 0.003530867 |
| 0.458635532 | 3.749159685 | 0.000177428 | 0.003536211 |
| 0.115171903 | -3.748314045 | 0.000178027 | 0.003546415 |
| 0.191773574 | -3.74818716 | 0.000178117 | 0.003546471 |
| 2.260393946 | -3.747375389 | 0.000178695 | 0.003556223 |
| 0.097983845 | 3.74657321 | 0.000179267 | 0.003565864 |
| 0.189772345 | -3.746246479 | 0.0001795 | 0.003568763 |
| 0.094747917 | -3.746052123 | 0.000179639 | 0.003569782 |
| 0.134892614 | -3.745136958 | 0.000180295 | 0.00358107 |
| 2.224688661 | -3.744782578 | 0.00018055 | 0.003583217 |
| 0.071219245 | 3.744676111 | 0.000180627 | 0.003583217 |
| 0.132042969 | -3.744618761 | 0.000180668 | 0.003583217 |
| 0.098294231 | -3.744459991 | 0.000180782 | 0.003583736 |
| 0.142831527 | -3.74421811 | 0.000180956 | 0.003585441 |
| 0.131204582 | -3.74390742 | 0.00018118 | 0.003588132 |
| 0.575255711 | -3.742083706 | 0.000182501 | 0.003612519 |
| 0.272167662 | -3.7403025 | 0.000183799 | 0.003636446 |
| 2.252312523 | -3.739487028 | 0.000184396 | 0.003646488 |
| 2.252226985 | -3.738408513 | 0.000185189 | 0.003660383 |
| 0.083050617 | -3.738002527 | 0.000185488 | 0.003663156 |
| 0.167586187 | -3.737967164 | 0.000185514 | 0.003663156 |
| 0.148736136 | -3.7378443 | 0.000185605 | 0.003663156 |
| 0.132201168 | 3.737729596 | 0.000185689 | 0.003663156 |
| 2.199342956 | 3.736484536 | 0.000186611 | 0.003674202 |
| 2.199342956 | 3.736484536 | 0.000186611 | 0.003674202 |
| 2.199342956 | 3.736484536 | 0.000186611 | 0.003674202 |
| 2.199342956 | 3.736484536 | 0.000186611 | 0.003674202 |
| 0.091944342 | -3.735976865 | 0.000186988 | 0.003679841 |
| 0.061233357 | -3.735193831 | 0.000187571 | 0.003689525 |
| 2.780897271 | 3.734371403 | 0.000188185 | 0.003699811 |
| 0.171587625 | -3.734137625 | 0.000188359 | 0.003701459 |

| | | | |
|---|---|---|---|
| 0.158577501 | 3.732782983 | 0.000189376 | 0.003719632 |
| 0.25152171 | -3.731902124 | 0.000190039 | 0.003730864 |
| 0.405177474 | -3.731480365 | 0.000190358 | 0.003734099 |
| 0.18751583 | -3.731331763 | 0.00019047 | 0.003734099 |
| 0.878019765 | 3.731319297 | 0.00019048 | 0.003734099 |
| 0.095438578 | 3.730368254 | 0.0001912 | 0.003746416 |
| 0.121027677 | -3.729664334 | 0.000191735 | 0.003755088 |
| 2.245789169 | 3.729018619 | 0.000192227 | 0.00376291 |
| 0.206380851 | -3.728436002 | 0.000192672 | 0.003769803 |
| 0.197565103 | 3.728142827 | 0.000192896 | 0.003772375 |
| 0.354167468 | 3.727451365 | 0.000193426 | 0.003780918 |
| 0.335463738 | -3.726153456 | 0.000194424 | 0.003798603 |
| 0.366166027 | -3.725365375 | 0.000195033 | 0.003808661 |
| 2.221334203 | -3.724483311 | 0.000195716 | 0.003820167 |
| 0.262298918 | -3.72432796 | 0.000195836 | 0.003820685 |
| 0.081317357 | -3.723993578 | 0.000196096 | 0.003823917 |
| 0.237204347 | 3.723500935 | 0.000196479 | 0.003827761 |
| 0.201578774 | -3.723427763 | 0.000196536 | 0.003827761 |
| 0.155696824 | -3.723377247 | 0.000196575 | 0.003827761 |
| 0.057858586 | -3.723240385 | 0.000196682 | 0.003828004 |
| 0.317109057 | -3.722434719 | 0.000197311 | 0.003838406 |
| 0.818333216 | 3.722147387 | 0.000197536 | 0.00384094 |
| 2.235515604 | -3.721436506 | 0.000198093 | 0.003849929 |
| 0.582349151 | -3.720756284 | 0.000198627 | 0.003858471 |
| 1.411114909 | -3.719441457 | 0.000199664 | 0.003876758 |
| 2.339291843 | -3.718925575 | 0.000200072 | 0.003882829 |
| 0.099908772 | -3.718533804 | 0.000200382 | 0.003886999 |
| 1.215554446 | 3.718217722 | 0.000200633 | 0.003890009 |
| 0.125561416 | 3.71743951 | 0.000201252 | 0.003900148 |
| 0.077647532 | 3.716127399 | 0.0002023 | 0.003918579 |
| 0.124971999 | -3.715714054 | 0.000202631 | 0.003923122 |
| 0.33212995 | 3.712715308 | 0.000205047 | 0.003968025 |
| 2.202448728 | 3.711674519 | 0.000205893 | 0.003982485 |
| 0.101905155 | 3.711286486 | 0.000206209 | 0.003985875 |
| 0.075311495 | 3.711218478 | 0.000206264 | 0.003985875 |
| 0.164795234 | -3.71078428 | 0.000206618 | 0.003990822 |
| 2.266057979 | 3.710120477 | 0.000207161 | 0.0039994 |
| 0.135045706 | -3.707706269 | 0.000209145 | 0.004035795 |
| 0.268451221 | 3.707225687 | 0.000209542 | 0.00404154 |
| 0.265044477 | -3.706591237 | 0.000210068 | 0.004049752 |
| 0.094928452 | -3.706143405 | 0.000210439 | 0.004052758 |
| 0.451857998 | 3.706117648 | 0.000210461 | 0.004052758 |
| 2.249091002 | -3.706043061 | 0.000210523 | 0.004052758 |
| 0.901248291 | -3.70557752 | 0.00021091 | 0.004055863 |
| 2.242849218 | -3.705489213 | 0.000210983 | 0.004055863 |

| | | | |
|---|---|---|---|
| 2.242849218 | -3.705489213 | 0.000210983 | 0.004055863 |
| 0.103239877 | 3.705228209 | 0.0002112 | 0.004058124 |
| 0.124056187 | 3.704976526 | 0.00021141 | 0.004060236 |
| 0.169878479 | -3.704129715 | 0.000212118 | 0.004071899 |
| 0.080032318 | -3.701323599 | 0.000214478 | 0.00411526 |
| 0.166729472 | -3.69980278 | 0.000215767 | 0.004138046 |
| 0.060730539 | 3.698950671 | 0.000216493 | 0.004150004 |
| 0.434641556 | 3.698181001 | 0.00021715 | 0.004156474 |
| 0.109373545 | 3.698159474 | 0.000217168 | 0.004156474 |
| 2.242111104 | -3.697957419 | 0.000217341 | 0.004156474 |
| 2.242111104 | -3.697957419 | 0.000217341 | 0.004156474 |
| 2.242111104 | -3.697957419 | 0.000217341 | 0.004156474 |
| 0.365061168 | 3.697710217 | 0.000217553 | 0.004158567 |
| 2.329499057 | 3.697543278 | 0.000217696 | 0.004159346 |
| 2.198614655 | 3.696325502 | 0.000218742 | 0.004177375 |
| 0.186995187 | -3.695525338 | 0.000219433 | 0.004188587 |
| 0.274872294 | 3.695351148 | 0.000219583 | 0.004189493 |
| 0.575734168 | 3.694587074 | 0.000220244 | 0.004200139 |
| 2.327434378 | 3.694329109 | 0.000220468 | 0.004202434 |
| 2.262974798 | 3.693639781 | 0.000221067 | 0.004211874 |
| 0.137513562 | -3.691776233 | 0.000222693 | 0.004240874 |
| 2.229756447 | -3.691525672 | 0.000222913 | 0.004243068 |
| 0.095199812 | 3.690913151 | 0.00022345 | 0.004250906 |
| 0.207208081 | -3.690818308 | 0.000223534 | 0.004250906 |
| 2.242854954 | -3.690639338 | 0.000223691 | 0.004251909 |
| 0.319905188 | -3.689242954 | 0.000224922 | 0.004272234 |
| 0.273891545 | 3.689188443 | 0.000224971 | 0.004272234 |
| 0.175414934 | 3.687309344 | 0.000226638 | 0.004301886 |
| 0.30134663 | 3.685442971 | 0.000228305 | 0.004331513 |
| 0.275781124 | -3.68415286 | 0.000229465 | 0.004351478 |
| 0.096030805 | 3.683743188 | 0.000229834 | 0.004356449 |
| 0.053528201 | -3.682259899 | 0.000231176 | 0.00437984 |
| 0.18130104 | -3.681362224 | 0.000231991 | 0.004393244 |
| 0.422335755 | 3.680944162 | 0.000232372 | 0.004397109 |
| 0.532374292 | 3.680900677 | 0.000232412 | 0.004397109 |
| 0.2620428 | 3.678449007 | 0.000234657 | 0.00443752 |
| 0.243257474 | -3.677789065 | 0.000235264 | 0.004446945 |
| 0.394017724 | -3.676810704 | 0.000236168 | 0.004460563 |
| 2.242001019 | -3.676771709 | 0.000236204 | 0.004460563 |
| 0.138384785 | -3.674486018 | 0.000238329 | 0.004498592 |
| 0.391352064 | -3.674114093 | 0.000238676 | 0.004503059 |
| 0.076367893 | 3.67393701 | 0.000238842 | 0.004504092 |
| 0.090537215 | 3.672998937 | 0.00023972 | 0.00451857 |
| 0.141679832 | -3.672111998 | 0.000240554 | 0.004532184 |
| 2.263174167 | 3.671883985 | 0.000240769 | 0.004534129 |

| | | | |
|---|---|---|---|
| 0.242168643 | -3.671065606 | 0.000241541 | 0.004546568 |
| 0.125892604 | -3.66988666 | 0.000242658 | 0.004565475 |
| 0.23255363 | 3.669338465 | 0.000243179 | 0.004573159 |
| 0.314624569 | 3.668340839 | 0.00024413 | 0.004588914 |
| 0.221102896 | 3.667088377 | 0.000245328 | 0.00460931 |
| 0.129801158 | 3.666362365 | 0.000246025 | 0.004620274 |
| 0.091512702 | -3.665868659 | 0.0002465 | 0.004627061 |
| 2.27787899 | 3.665423414 | 0.00024693 | 0.00463298 |
| 2.295958029 | -3.665214852 | 0.000247131 | 0.004634619 |
| 0.189734519 | -3.66509495 | 0.000247247 | 0.004634653 |
| 0.203533608 | 3.662692109 | 0.000249578 | 0.004675787 |
| 0.113517982 | -3.662596932 | 0.000249671 | 0.004675787 |
| 0.291503609 | -3.661934747 | 0.000250318 | 0.004685734 |
| 0.094935956 | 3.661324846 | 0.000250914 | 0.004694743 |
| 0.309459003 | 3.661157894 | 0.000251078 | 0.004695643 |
| 0.161877637 | 3.66034885 | 0.000251872 | 0.004708329 |
| 2.90349673 | 3.659155545 | 0.000253048 | 0.004728132 |
| 0.224720123 | 3.658114518 | 0.000254078 | 0.004745192 |
| 0.076838677 | 3.657509547 | 0.000254678 | 0.004752949 |
| 2.234355638 | 3.65746035 | 0.000254727 | 0.004752949 |
| 0.075405234 | -3.656770222 | 0.000255413 | 0.004763572 |
| 0.748892946 | 3.65634825 | 0.000255834 | 0.004769229 |
| 0.082625247 | 3.654662622 | 0.00025752 | 0.004798471 |
| 0.109677236 | -3.652273124 | 0.000259929 | 0.004841137 |
| 0.89292196 | 3.651731176 | 0.000260478 | 0.004849145 |
| 0.462758564 | 3.649623312 | 0.000262625 | 0.004886871 |
| 0.194082569 | -3.648379819 | 0.000263899 | 0.004908334 |
| 0.29952788 | -3.6476005 | 0.000264701 | 0.00492099 |
| 0.074765737 | 3.64635435 | 0.000265987 | 0.004942644 |
| 0.071429012 | -3.646007072 | 0.000266347 | 0.004947064 |
| 2.248221231 | -3.645134206 | 0.000267252 | 0.004961618 |
| 0.196327781 | -3.64449387 | 0.000267919 | 0.004971717 |
| 0.079252818 | 3.643462443 | 0.000268995 | 0.004989414 |
| 2.261198395 | 3.641811972 | 0.000270726 | 0.005019229 |
| 0.202677998 | 3.641492481 | 0.000271062 | 0.005023173 |
| 2.273753618 | 3.640673041 | 0.000271926 | 0.005036892 |
| 0.130556223 | 3.64008976 | 0.000272543 | 0.005045699 |
| 0.056139889 | -3.63995604 | 0.000272685 | 0.005045699 |
| 0.391032761 | -3.639810565 | 0.000272839 | 0.005045699 |
| 0.080669086 | -3.639672435 | 0.000272985 | 0.005045699 |
| 0.17277338 | -3.639637406 | 0.000273022 | 0.005045699 |
| 0.328732005 | 3.639015414 | 0.000273682 | 0.005055602 |
| 0.423302996 | 3.638443348 | 0.000274291 | 0.005064542 |
| 0.196018032 | -3.637793745 | 0.000274983 | 0.005075024 |
| 0.330366568 | 3.637201892 | 0.000275616 | 0.005084388 |

| | | | |
|---|---|---|---|
| 0.407618469 | -3.636972442 | 0.000275861 | 0.00508661 |
| 0.141995308 | -3.636246284 | 0.00027664 | 0.005098651 |
| 2.252384188 | 3.634298254 | 0.000278738 | 0.005130966 |
| 0.097419678 | 3.63429215 | 0.000278745 | 0.005130966 |
| 0.144361886 | 3.634267215 | 0.000278772 | 0.005130966 |
| 0.160475852 | 3.633589504 | 0.000279505 | 0.005142141 |
| 2.251564344 | -3.633458005 | 0.000279648 | 0.005142437 |
| 2.300173985 | 3.632875205 | 0.000280281 | 0.00515174 |
| 0.450046571 | -3.632550924 | 0.000280633 | 0.005155889 |
| 0.341764958 | 3.632254558 | 0.000280956 | 0.00515864 |
| 0.081165387 | 3.632180282 | 0.000281037 | 0.00515864 |
| 0.149718263 | 3.631906857 | 0.000281335 | 0.00516178 |
| 2.279627522 | -3.631018077 | 0.000282305 | 0.005177255 |
| 0.142702155 | -3.630418465 | 0.000282962 | 0.00518497 |
| 0.205460578 | -3.630401036 | 0.000282981 | 0.00518497 |
| 0.111041589 | 3.629318266 | 0.000284171 | 0.00520442 |
| 0.166575333 | 3.628732204 | 0.000284816 | 0.005213899 |
| 0.120787693 | 3.624442709 | 0.000289585 | 0.00529881 |
| 0.256177724 | -3.623758758 | 0.000290352 | 0.005310459 |
| 0.088649348 | 3.623552306 | 0.000290584 | 0.005312311 |
| 0.307815013 | 3.622757776 | 0.000291479 | 0.005326266 |
| 0.712910834 | 3.622590865 | 0.000291667 | 0.005327311 |
| 0.069592859 | 3.621816182 | 0.000292542 | 0.005340894 |
| 0.238212002 | -3.62109463 | 0.000293359 | 0.00535341 |
| 0.373615517 | 3.620407066 | 0.00029414 | 0.005363233 |
| 2.30277266 | -3.620388251 | 0.000294161 | 0.005363233 |
| 0.222003676 | 3.62020518 | 0.000294369 | 0.005364623 |
| 0.10525337 | 3.620065308 | 0.000294529 | 0.005365119 |
| 2.239875187 | 3.618722142 | 0.000296061 | 0.005390623 |
| 2.384138224 | 3.618293737 | 0.000296552 | 0.005397135 |
| 0.157080949 | -3.617991742 | 0.000296898 | 0.005401017 |
| 0.153668483 | 3.616147251 | 0.00029902 | 0.005435357 |
| 0.103985657 | 3.616118995 | 0.000299053 | 0.005435357 |
| 0.270000381 | -3.615214234 | 0.000300099 | 0.005448677 |
| 0.167280659 | 3.615152166 | 0.000300171 | 0.005448677 |
| 2.830282386 | -3.615137889 | 0.000300188 | 0.005448677 |
| 0.427898421 | -3.614176629 | 0.000301304 | 0.005466489 |
| 0.138006511 | -3.613099594 | 0.000302558 | 0.005486807 |
| 0.430231289 | 3.612964058 | 0.000302717 | 0.005487229 |
| 0.147022099 | -3.612627325 | 0.00030311 | 0.005491914 |
| 0.151220585 | 3.611704514 | 0.000304191 | 0.005509042 |
| 2.263630562 | -3.611410869 | 0.000304536 | 0.005512829 |
| 2.253623499 | 3.610965208 | 0.00030506 | 0.005519723 |
| 0.179205067 | 3.610855989 | 0.000305188 | 0.005519723 |
| 0.268695414 | -3.60962675 | 0.000306638 | 0.005543479 |

| | | | |
|---|---|---|---|
| 0.154512634 | 3.609303872 | 0.00030702 | 0.005547916 |
| 2.308941729 | -3.60810474 | 0.000308442 | 0.005570333 |
| 0.091417471 | 3.608027021 | 0.000308534 | 0.005570333 |
| 2.288663369 | 3.607400182 | 0.00030928 | 0.005581325 |
| 0.254369263 | -3.606248232 | 0.000310656 | 0.00560366 |
| 2.278170532 | -3.605088979 | 0.000312046 | 0.005626238 |
| 0.437053955 | 3.604717796 | 0.000312492 | 0.005631787 |
| 0.387663907 | 3.603670602 | 0.000313755 | 0.005652032 |
| 0.466560327 | 3.603081501 | 0.000314467 | 0.005662353 |
| 0.109096215 | 3.601266248 | 0.000316671 | 0.005699518 |
| 0.21127231 | 3.600830535 | 0.000317202 | 0.005706553 |
| 0.152436805 | -3.599315958 | 0.000319055 | 0.00573556 |
| 0.318061631 | 3.599282174 | 0.000319097 | 0.00573556 |
| 0.210394121 | -3.599111989 | 0.000319306 | 0.005736779 |
| 2.301040867 | -3.598427943 | 0.000320147 | 0.005749345 |
| 0.231051161 | 3.597739761 | 0.000320995 | 0.005762029 |
| 0.070332171 | 3.59736722 | 0.000321454 | 0.005767739 |
| 0.082333155 | 3.596671894 | 0.000322315 | 0.005780621 |
| 0.102542756 | 3.595907099 | 0.000323263 | 0.005795076 |
| 0.074563654 | 3.594542667 | 0.000324962 | 0.005822962 |
| 0.303340068 | -3.592634623 | 0.000327351 | 0.005863196 |
| 0.138858481 | -3.592447784 | 0.000327586 | 0.005864819 |
| 0.080877737 | 3.591422555 | 0.000328878 | 0.005885351 |
| 0.129356216 | -3.591152262 | 0.000329219 | 0.005888867 |
| 2.236160135 | 3.590809949 | 0.000329652 | 0.005893409 |
| 0.147358155 | -3.590722145 | 0.000329763 | 0.005893409 |
| 0.119573324 | 3.589460672 | 0.000331363 | 0.005919398 |
| 0.137397839 | 3.588674156 | 0.000332364 | 0.005933345 |
| 0.540520024 | 3.588618079 | 0.000332435 | 0.005933345 |
| 0.147328197 | -3.587384657 | 0.000334011 | 0.005958857 |
| 0.19583512 | -3.587199426 | 0.000334249 | 0.005960475 |
| 0.164099322 | -3.586599097 | 0.000335019 | 0.005971589 |
| 0.150530262 | -3.586446923 | 0.000335214 | 0.005972455 |
| 0.149126016 | -3.585267522 | 0.000336733 | 0.005996883 |
| 0.209962489 | -3.584092149 | 0.000338253 | 0.006021312 |
| 0.068724894 | 3.58392398 | 0.000338471 | 0.006022555 |
| 0.205656828 | -3.583107693 | 0.000339531 | 0.006038772 |
| 0.076263903 | -3.582360171 | 0.000340504 | 0.006051906 |
| 0.142015993 | 3.582311994 | 0.000340567 | 0.006051906 |
| 0.172422093 | 3.5802634 | 0.000343248 | 0.006096889 |
| 0.22486026 | 3.580124472 | 0.000343431 | 0.006097467 |
| 0.087564127 | -3.579471501 | 0.00034429 | 0.006110054 |
| 0.160940665 | -3.579167657 | 0.00034469 | 0.006114493 |
| 0.215070911 | 3.579010623 | 0.000344897 | 0.0061155 |
| 0.588593841 | 3.578662592 | 0.000345357 | 0.006118109 |

| | | | |
|---|---|---|---|
| 0.14184497 | 3.578642823 | 0.000345383 | 0.006118109 |
| 0.058735134 | 3.578533752 | 0.000345527 | 0.006118109 |
| 2.303422748 | 3.578443543 | 0.000345647 | 0.006118109 |
| 2.29165646 | -3.578240674 | 0.000345915 | 0.006120194 |
| 2.261734849 | 3.57708375 | 0.000347449 | 0.006143249 |
| 2.278870254 | 3.577030145 | 0.00034752 | 0.006143249 |
| 0.088848844 | 3.576423161 | 0.000348328 | 0.006154848 |
| 0.323955638 | -3.573605478 | 0.000352099 | 0.00621879 |
| 0.330495268 | -3.572075197 | 0.000354164 | 0.006252534 |
| 2.264307354 | -3.569352943 | 0.000357864 | 0.00631512 |
| 0.112473113 | 3.566246665 | 0.000362131 | 0.006387637 |
| 0.586067266 | 3.564921714 | 0.000363965 | 0.006417208 |
| 2.309877181 | -3.564693224 | 0.000364282 | 0.006418178 |
| 2.850271955 | 3.564654682 | 0.000364336 | 0.006418178 |
| 0.393645437 | -3.564202689 | 0.000364964 | 0.006426462 |
| 2.296718567 | -3.563455755 | 0.000366004 | 0.006441994 |
| 2.302411805 | 3.562276092 | 0.000367653 | 0.006468219 |
| 0.296905316 | -3.561903906 | 0.000368175 | 0.006474596 |
| 2.306200842 | -3.560933007 | 0.000369539 | 0.006495777 |
| 0.399148774 | -3.560506123 | 0.000370141 | 0.006503535 |
| 0.330026543 | -3.560202393 | 0.000370569 | 0.006508249 |
| 0.119431532 | 3.55934999 | 0.000371774 | 0.006526589 |
| 0.094533928 | -3.557355394 | 0.000374607 | 0.006573491 |
| 0.138896201 | 3.556356746 | 0.000376033 | 0.006595671 |
| 2.302566396 | 3.556053089 | 0.000376468 | 0.006600447 |
| 0.234191886 | 3.555623203 | 0.000377084 | 0.0066084 |
| 0.193250893 | -3.554488673 | 0.000378715 | 0.006634118 |
| 0.093067726 | -3.554032844 | 0.000379372 | 0.006642765 |
| 0.405469948 | -3.553562398 | 0.000380051 | 0.006651793 |
| 0.081433835 | 3.553173906 | 0.000380613 | 0.006658758 |
| 0.168055221 | 3.551110144 | 0.00038361 | 0.006708305 |
| 0.275909074 | 3.550761149 | 0.000384119 | 0.006714318 |
| 2.30437169 | -3.550075565 | 0.000385121 | 0.006727678 |
| 0.250011454 | 3.550011667 | 0.000385214 | 0.006727678 |
| 0.174690416 | -3.549388157 | 0.000386127 | 0.006740734 |
| 2.252935748 | 3.548001145 | 0.000388167 | 0.006773423 |
| 0.127112542 | 3.547747952 | 0.00038854 | 0.006774403 |
| 0.152061715 | -3.547737028 | 0.000388556 | 0.006774403 |
| 0.618332188 | 3.545752907 | 0.000391493 | 0.006822686 |
| 0.047457954 | 3.545255962 | 0.000392232 | 0.006828674 |
| 0.44738257 | 3.545210717 | 0.000392299 | 0.006828674 |
| 0.08852453 | -3.545183042 | 0.000392341 | 0.006828674 |
| 0.221424985 | 3.542500138 | 0.000396353 | 0.006895562 |
| 0.343381912 | -3.542300748 | 0.000396653 | 0.006897825 |
| 0.21943651 | -3.541941064 | 0.000397194 | 0.006904285 |

| | | | |
|---|---|---|---|
| 0.222699371 | -3.541580151 | 0.000397738 | 0.006910783 |
| 0.421622381 | -3.541281339 | 0.000398189 | 0.006915659 |
| 2.26925284 | 3.541033115 | 0.000398564 | 0.006919213 |
| 2.242672743 | 3.540564397 | 0.000399272 | 0.006928557 |
| 0.074642215 | -3.540315445 | 0.000399649 | 0.006932138 |
| 0.051534216 | 3.539536428 | 0.00040083 | 0.006946902 |
| 0.158904476 | 3.539528863 | 0.000400842 | 0.006946902 |
| 0.107533988 | 3.539309872 | 0.000401175 | 0.006947056 |
| 0.148323967 | 3.539298076 | 0.000401193 | 0.006947056 |
| 0.090630748 | 3.538245031 | 0.000402796 | 0.006971853 |
| 2.301175362 | 3.53767726 | 0.000403663 | 0.006983887 |
| 0.28604788 | -3.536515911 | 0.000405442 | 0.007011682 |
| 2.310306834 | 3.532825553 | 0.000411144 | 0.007107262 |
| 0.107059519 | 3.532240925 | 0.000412054 | 0.007119967 |
| 0.20505716 | -3.531756375 | 0.000412809 | 0.007129995 |
| 0.386361444 | 3.531394279 | 0.000413375 | 0.007136732 |
| 1.08219323 | 3.529533563 | 0.000416293 | 0.007184056 |
| 0.303972424 | 3.52910059 | 0.000416975 | 0.00719033 |
| 0.926460206 | 3.529078025 | 0.00041701 | 0.00719033 |
| 0.109756801 | 3.528295913 | 0.000418244 | 0.007208553 |
| 0.812964817 | 3.526921687 | 0.000420421 | 0.007243 |
| 0.145753626 | -3.526324843 | 0.00042137 | 0.00725627 |
| 2.290726479 | -3.526079305 | 0.000421761 | 0.007259926 |
| 2.276662848 | -3.52579397 | 0.000422215 | 0.007264676 |
| 0.109907661 | -3.525306874 | 0.000422992 | 0.00727219 |
| 0.221779643 | -3.525296084 | 0.00042301 | 0.00727219 |
| 1.307199593 | 3.524876441 | 0.00042368 | 0.007280641 |
| 0.105909515 | 3.524535023 | 0.000424227 | 0.00728695 |
| 0.084175247 | 3.524354937 | 0.000424515 | 0.007288825 |
| 0.333204472 | 3.523501678 | 0.000425884 | 0.007309248 |
| 0.171240063 | -3.523073336 | 0.000426573 | 0.007317982 |
| 0.718438864 | 3.522330479 | 0.000427771 | 0.007335426 |
| 0.262021579 | -3.522209856 | 0.000427965 | 0.00733567 |
| 0.201778594 | 3.521501225 | 0.000429111 | 0.007352205 |
| 0.116967587 | -3.520571119 | 0.000430618 | 0.007374931 |
| 0.060772189 | -3.519995013 | 0.000431555 | 0.007387857 |
| 0.075562984 | 3.519493959 | 0.000432371 | 0.00739871 |
| 0.303779471 | -3.518056542 | 0.00043472 | 0.007435774 |
| 0.121805066 | 3.517527087 | 0.000435588 | 0.007447491 |
| 0.206894639 | 3.517218233 | 0.000436095 | 0.007453028 |
| 1.353905176 | -3.515846557 | 0.000438354 | 0.00748849 |
| 0.086226596 | 3.515357743 | 0.000439162 | 0.007499138 |
| 0.285073798 | 3.515093783 | 0.000439599 | 0.007503444 |
| 2.398227099 | -3.514856217 | 0.000439992 | 0.007507008 |
| 0.245883119 | -3.513822635 | 0.000441708 | 0.007533116 |

| | | | |
|---|---|---|---|
| 0.143310843 | 3.512975476 | 0.000443118 | 0.007554007 |
| 0.186403421 | -3.512628151 | 0.000443698 | 0.007559116 |
| 0.073557328 | -3.512573084 | 0.00044379 | 0.007559116 |
| 0.162382646 | -3.512357404 | 0.00044415 | 0.007562086 |
| 0.151348372 | -3.510128726 | 0.00044789 | 0.007622563 |
| 0.243501199 | -3.509232309 | 0.000449402 | 0.007645102 |
| 2.335259269 | 3.509036579 | 0.000449733 | 0.007647531 |
| 2.247082002 | 3.508816755 | 0.000450105 | 0.007650654 |
| 2.28127305 | -3.5086271 | 0.000450426 | 0.007652912 |
| 2.309878272 | 3.507504131 | 0.000452331 | 0.007682075 |
| 0.517834605 | 3.506908692 | 0.000453345 | 0.00769607 |
| 0.071909219 | -3.506652096 | 0.000453782 | 0.007697866 |
| 0.077804558 | 3.506624484 | 0.000453829 | 0.007697866 |
| 0.285608952 | 3.506074568 | 0.000454768 | 0.007710571 |
| 2.293643047 | -3.504310158 | 0.000457792 | 0.007758608 |
| 0.152145187 | 3.503346328 | 0.000459452 | 0.007783494 |
| 0.221336819 | 3.503051437 | 0.000459961 | 0.007788871 |
| 0.245058187 | -3.502533094 | 0.000460857 | 0.007800793 |
| 0.321278252 | 3.502299917 | 0.00046126 | 0.00780299 |
| 0.101544204 | 3.50223634 | 0.00046137 | 0.00780299 |
| 0.276914135 | 3.501747873 | 0.000462217 | 0.007813848 |
| 0.448404499 | 3.501644272 | 0.000462397 | 0.007813848 |
| 2.29287222 | -3.501092046 | 0.000463356 | 0.007826805 |
| 0.892634405 | 3.500951361 | 0.0004636 | 0.007827686 |
| 0.489356602 | -3.500355278 | 0.000464638 | 0.007841955 |
| 0.142781215 | 3.499301131 | 0.000466479 | 0.00786976 |
| 0.127567772 | 3.498972315 | 0.000467055 | 0.007874192 |
| 0.184596012 | -3.498862154 | 0.000467248 | 0.007874192 |
| 0.916707435 | -3.49881929 | 0.000467323 | 0.007874192 |
| 0.411754192 | -3.49805856 | 0.000468658 | 0.007893416 |
| 0.160593014 | -3.495807274 | 0.00047263 | 0.007957014 |
| 0.496573936 | -3.495353851 | 0.000473434 | 0.007967246 |
| 0.105222255 | -3.494490169 | 0.000474968 | 0.007989761 |
| 0.072295135 | -3.494120917 | 0.000475626 | 0.007997512 |
| 2.284315198 | -3.493376064 | 0.000476954 | 0.008016539 |
| 0.111065364 | 3.492475388 | 0.000478566 | 0.008040299 |
| 0.195028234 | 3.492168816 | 0.000479115 | 0.00804351 |
| 0.144849034 | -3.492148117 | 0.000479152 | 0.00804351 |
| 0.182155422 | -3.490681733 | 0.00048179 | 0.008084445 |
| 0.282460116 | -3.490219913 | 0.000482623 | 0.008095089 |
| 2.454648965 | 3.489996925 | 0.000483026 | 0.008098505 |
| 0.046469472 | 3.489591201 | 0.00048376 | 0.008107466 |
| 0.075845735 | -3.487587636 | 0.000487399 | 0.008165091 |
| 2.312983314 | 3.486344405 | 0.00048967 | 0.008199756 |
| 2.31293442 | 3.486204358 | 0.000489927 | 0.008199764 |

| | | | |
|---|---|---|---|
| 0.064458903 | 3.486123899 | 0.000490074 | 0.008199764 |
| 2.29083092 | 3.484897569 | 0.000492325 | 0.008234047 |
| 2.295617662 | 3.484387696 | 0.000493264 | 0.00824387 |
| 2.289668785 | -3.484358472 | 0.000493318 | 0.00824387 |
| 0.265223864 | -3.484099156 | 0.000493797 | 0.008244073 |
| 0.882012044 | -3.484028624 | 0.000493927 | 0.008244073 |
| 0.886898714 | 3.484022062 | 0.000493939 | 0.008244073 |
| 0.301786531 | -3.4832645 | 0.000495339 | 0.008260803 |
| 2.270180844 | 3.483259754 | 0.000495347 | 0.008260803 |
| 0.618152619 | -3.482825801 | 0.000496151 | 0.008270812 |
| 0.040001436 | 3.482630616 | 0.000496513 | 0.008273452 |
| 0.067860092 | 3.482297955 | 0.00049713 | 0.008280344 |
| 0.122004478 | -3.481899628 | 0.00049787 | 0.008289275 |
| 2.313521176 | -3.481376515 | 0.000498844 | 0.008301873 |
| 0.203452021 | -3.481273693 | 0.000499035 | 0.008301873 |
| 0.131987079 | 3.480050748 | 0.000501319 | 0.008334173 |
| 0.246307545 | -3.48001439 | 0.000501387 | 0.008334173 |
| 0.213800207 | -3.479696526 | 0.000501982 | 0.008340656 |
| 0.141428226 | -3.478317108 | 0.000504573 | 0.008380275 |
| 0.116910092 | 3.477864576 | 0.000505425 | 0.008391008 |
| 0.204543364 | 3.477600595 | 0.000505923 | 0.008394409 |
| 2.309910772 | 3.477537121 | 0.000506043 | 0.008394409 |
| 0.350975848 | -3.47625465 | 0.000508469 | 0.008431216 |
| 0.177242344 | -3.474202865 | 0.000512373 | 0.008492491 |
| 0.391959373 | -3.473489423 | 0.000513738 | 0.008511632 |
| 0.193884536 | -3.473076054 | 0.00051453 | 0.008520739 |
| 0.433212682 | 3.47295923 | 0.000514754 | 0.008520739 |
| 0.103301529 | 3.472874519 | 0.000514916 | 0.008520739 |
| 0.194979043 | 3.472520143 | 0.000515596 | 0.008528525 |
| 0.134437952 | -3.471903502 | 0.000516782 | 0.008544662 |
| 0.246181856 | 3.471279166 | 0.000517985 | 0.00855785 |
| 2.309146464 | 3.471203766 | 0.000518131 | 0.00855785 |
| 1.0468767 | 3.471162076 | 0.000518211 | 0.00855785 |
| 2.387408086 | 3.470603931 | 0.000519289 | 0.008572175 |
| 1.155214293 | -3.470055111 | 0.000520352 | 0.008586224 |
| 0.090344583 | -3.469725055 | 0.000520991 | 0.008593293 |
| 0.100772291 | 3.469496942 | 0.000521434 | 0.008597106 |
| 0.384481066 | -3.468810899 | 0.000522767 | 0.008615595 |
| 0.109616614 | 3.46811459 | 0.000524124 | 0.00863445 |
| 0.150546811 | -3.467595056 | 0.000525138 | 0.008647297 |
| 0.14195815 | -3.467497337 | 0.000525329 | 0.008647297 |
| 2.270252733 | 3.467266213 | 0.000525781 | 0.008651234 |
| 0.065317562 | 3.466838553 | 0.000526618 | 0.008659408 |
| 2.316714795 | -3.466794889 | 0.000526704 | 0.008659408 |
| 0.519072234 | 3.464881485 | 0.000530465 | 0.008717726 |

| | | | |
|---|---|---|---|
| 0.165769143 | -3.463886315 | 0.000532431 | 0.008746505 |
| 0.958047441 | -3.463690908 | 0.000532818 | 0.008749325 |
| 0.079778983 | -3.463279327 | 0.000533634 | 0.008759183 |
| 2.312330472 | 3.462949784 | 0.000534288 | 0.008766378 |
| 0.437714376 | -3.462190363 | 0.000535798 | 0.008787607 |
| 0.176285598 | -3.461128951 | 0.000537915 | 0.008818771 |
| 0.482053961 | 3.460503054 | 0.000539167 | 0.008835734 |
| 0.098582157 | 3.460338839 | 0.000539496 | 0.008837563 |
| 0.1789801 | 3.459160714 | 0.000541861 | 0.008872736 |
| 0.171744103 | 3.458772788 | 0.000542642 | 0.008881947 |
| 0.186770783 | 3.45857175 | 0.000543048 | 0.008885002 |
| 0.122036096 | 3.458089555 | 0.000544021 | 0.00889734 |
| 0.06234641 | 3.457612959 | 0.000544984 | 0.008909509 |
| 0.421768293 | 3.457181775 | 0.000545857 | 0.008919346 |
| 0.187536134 | -3.456995478 | 0.000546234 | 0.008919346 |
| 0.120141937 | 3.456990745 | 0.000546244 | 0.008919346 |
| 0.192765394 | 3.455627787 | 0.000549013 | 0.008960966 |
| 0.106476798 | 3.455471663 | 0.000549331 | 0.008962559 |
| 0.444498156 | -3.455136213 | 0.000550015 | 0.008970118 |
| 0.116981314 | 3.454392547 | 0.000551534 | 0.008991286 |
| 2.296655107 | 3.453855302 | 0.000552634 | 0.009005605 |
| 0.20020525 | 3.452415023 | 0.000555592 | 0.009049012 |
| 0.166618548 | -3.452342099 | 0.000555743 | 0.009049012 |
| 2.304774359 | -3.452213038 | 0.000556009 | 0.009049718 |
| 0.168134321 | -3.451905692 | 0.000556642 | 0.00905366 |
| 0.229214561 | -3.451879597 | 0.000556696 | 0.00905366 |
| 2.309574769 | -3.451074152 | 0.00055836 | 0.009073898 |
| 0.192130814 | -3.451061224 | 0.000558387 | 0.009073898 |
| 0.128191924 | 3.449726158 | 0.000561155 | 0.009115245 |
| 0.16756646 | -3.449206928 | 0.000562236 | 0.009124009 |
| 0.288789311 | 3.449152861 | 0.000562348 | 0.009124009 |
| 0.196885826 | 3.449136572 | 0.000562382 | 0.009124009 |
| 1.391770319 | 3.448820218 | 0.000563041 | 0.009124009 |
| 1.391770319 | 3.448820218 | 0.000563041 | 0.009124009 |
| 1.391770319 | 3.448820218 | 0.000563041 | 0.009124009 |
| 0.135961713 | 3.447502223 | 0.000565796 | 0.009164989 |
| 0.104212741 | -3.447301238 | 0.000566217 | 0.009168158 |
| 0.101589261 | -3.445264701 | 0.0005705 | 0.00923384 |
| 0.086172984 | -3.444599167 | 0.000571907 | 0.00925292 |
| 2.343391699 | 3.44299289 | 0.000575314 | 0.009301934 |
| 0.097039695 | 3.442955568 | 0.000575394 | 0.009301934 |
| 2.290025295 | 3.442075406 | 0.000577269 | 0.009328544 |
| 0.129910781 | -3.441628379 | 0.000578224 | 0.009340259 |
| 2.303833078 | 3.439120175 | 0.000583608 | 0.009423486 |
| 0.191882388 | 3.43775787 | 0.000586552 | 0.009465532 |

| | | | |
|---|---|---|---|
| 0.46036428 | 3.437699832 | 0.000586678 | 0.009465532 |
| 0.092690817 | 3.437380313 | 0.00058737 | 0.009472947 |
| 0.232007475 | -3.43643142 | 0.000589432 | 0.009502422 |
| 0.185374228 | 3.435912188 | 0.000590562 | 0.009511476 |
| 0.115541473 | 3.435792661 | 0.000590823 | 0.009511476 |
| 0.183888502 | 3.435789958 | 0.000590829 | 0.009511476 |
| 0.244212319 | -3.435744072 | 0.000590929 | 0.009511476 |
| 0.22365279 | -3.43337549 | 0.000596116 | 0.009591168 |
| 0.20071642 | -3.432491756 | 0.000598062 | 0.009618674 |
| 0.445395828 | 3.431874459 | 0.000599425 | 0.009636781 |
| 0.384802093 | 3.430979053 | 0.000601407 | 0.009664825 |
| 1.482713153 | 3.430147266 | 0.000603254 | 0.009690672 |
| 0.096822848 | 3.429216096 | 0.000605327 | 0.009720142 |
| 0.254458756 | -3.428150404 | 0.000607709 | 0.009754528 |
| 0.197815958 | 3.427113962 | 0.000610033 | 0.009787972 |
| 0.518099692 | 3.426955544 | 0.000610389 | 0.009789821 |
| 0.414296692 | 3.426308892 | 0.000611844 | 0.009809175 |
| 0.43594865 | -3.426205001 | 0.000612078 | 0.009809175 |
| 0.08297256 | -3.425849714 | 0.000612879 | 0.009818144 |
| 2.308282987 | -3.425443006 | 0.000613798 | 0.009828983 |
| 0.080015549 | 3.425277273 | 0.000614172 | 0.009831109 |
| 0.223350941 | 3.424942683 | 0.000614929 | 0.00983935 |
| 0.427100198 | -3.424757318 | 0.000615349 | 0.009842192 |
| 0.183112464 | -3.424056751 | 0.000616937 | 0.009863165 |
| 0.043188451 | 3.423965179 | 0.000617145 | 0.009863165 |
| 0.114147334 | 3.422265797 | 0.000621016 | 0.009920473 |
| 2.304398708 | 3.422176801 | 0.000621219 | 0.009920473 |
| 2.316562409 | -3.421850123 | 0.000621966 | 0.009925405 |
| 0.163705426 | -3.421828161 | 0.000622016 | 0.009925405 |
| 0.1079321 | 3.421135362 | 0.000623603 | 0.00994682 |
| 0.176340592 | -3.420008445 | 0.000626192 | 0.0099842 |
| 0.114539296 | -3.419862198 | 0.000626529 | 0.009985653 |
| 0.496338525 | -3.419551081 | 0.000627246 | 0.009993162 |
| 2.3080533 | -3.418728915 | 0.000629144 | 0.010019477 |
| 0.199932302 | -3.418535698 | 0.000629591 | 0.010022668 |
| 2.331786806 | -3.418429136 | 0.000629837 | 0.010022669 |
| 0.123807689 | -3.417875368 | 0.00063112 | 0.010039154 |
| 0.20250834 | 3.417515609 | 0.000631955 | 0.0100485 |
| 2.366157726 | -3.417328645 | 0.000632389 | 0.010051473 |
| 0.110303761 | -3.416336732 | 0.000634697 | 0.010084218 |
| 0.093462298 | 3.415380611 | 0.000636929 | 0.010115733 |
| 0.300588163 | -3.414966332 | 0.000637899 | 0.010124394 |
| 2.344011684 | 3.414868391 | 0.000638128 | 0.010124394 |
| 2.305263947 | 3.414828511 | 0.000638222 | 0.010124394 |
| 0.1570633 | -3.412360832 | 0.000644028 | 0.010212516 |

| | | | |
|---|---|---|---|
| 0.554937079 | -3.411953739 | 0.000644991 | 0.010223792 |
| 0.501838137 | -3.411732995 | 0.000645513 | 0.010228087 |
| 0.142659929 | 3.411172099 | 0.000646843 | 0.010245159 |
| 0.245206383 | -3.410254607 | 0.000649023 | 0.010272632 |
| 0.159334628 | -3.410229492 | 0.000649082 | 0.010272632 |
| 0.411431962 | 3.409798333 | 0.000650109 | 0.010284881 |
| 0.233471441 | -3.408864716 | 0.000652338 | 0.010316129 |
| 0.227753125 | -3.408328723 | 0.000653621 | 0.010332397 |
| 0.17171305 | 3.404845759 | 0.000662014 | 0.01046101 |
| 2.335495355 | -3.404706867 | 0.000662351 | 0.010462266 |
| 0.129472391 | 3.403908267 | 0.000664291 | 0.010488826 |
| 0.153439194 | 3.403737445 | 0.000664706 | 0.010491313 |
| 2.323066133 | -3.40362236 | 0.000664986 | 0.010491661 |
| 2.350555039 | 3.403224668 | 0.000665955 | 0.010502869 |
| 0.206268982 | 3.399225541 | 0.00067577 | 0.01064959 |
| 0.456689065 | -3.399220568 | 0.000675782 | 0.01064959 |
| 0.116947395 | 3.399105881 | 0.000676065 | 0.010649929 |
| 0.191679502 | -3.398715857 | 0.00067703 | 0.010660996 |
| 0.060658413 | 3.396716806 | 0.000681995 | 0.01073502 |
| 0.263672733 | -3.395539768 | 0.000684934 | 0.010777111 |
| 0.085801575 | -3.395085569 | 0.000686072 | 0.010790831 |
| 0.200158872 | -3.39497888 | 0.000686339 | 0.010790862 |
| 0.135981686 | 3.394375331 | 0.000687854 | 0.010810494 |
| 0.183644895 | 3.394042207 | 0.000688691 | 0.01081947 |
| 2.317971158 | -3.39354665 | 0.000689938 | 0.010833506 |
| 2.285415167 | 3.393475596 | 0.000690117 | 0.010833506 |
| 0.057414256 | 3.393080293 | 0.000691114 | 0.010844965 |
| 0.134760888 | 3.392555144 | 0.00069244 | 0.010861583 |
| 2.320828603 | 3.391067201 | 0.00069621 | 0.010911564 |
| 2.308564389 | -3.391057381 | 0.000696235 | 0.010911564 |
| 0.080814234 | 3.390911783 | 0.000696605 | 0.010911564 |
| 0.084405128 | 3.390874561 | 0.0006967 | 0.010911564 |
| 0.361499989 | -3.389591107 | 0.000699969 | 0.010956217 |
| 0.127447097 | 3.389543976 | 0.00070009 | 0.010956217 |
| 0.145959591 | 3.388824181 | 0.00070193 | 0.010980789 |
| 0.276675376 | 3.386469215 | 0.000707982 | 0.011071208 |
| 0.25986086 | 3.385546495 | 0.000710367 | 0.011103332 |
| 2.317718646 | -3.385463096 | 0.000710583 | 0.011103332 |
| 1.419597797 | 3.385202028 | 0.000711259 | 0.011107918 |
| 0.128201598 | -3.385079478 | 0.000711576 | 0.011107918 |
| 0.292153534 | -3.385033457 | 0.000711696 | 0.011107918 |
| 0.39443063 | -3.384881775 | 0.000712089 | 0.011108819 |
| 0.122020715 | -3.384800533 | 0.0007123 | 0.011108819 |
| 1.026288576 | 3.383568662 | 0.000715503 | 0.011154496 |
| 2.350984765 | -3.382924859 | 0.000717183 | 0.011176392 |

| | | | |
|---|---|---|---|
| 0.138451713 | -3.380297046 | 0.000724075 | 0.011279484 |
| 0.357827197 | -3.38003477 | 0.000724767 | 0.011285929 |
| 0.216694229 | -3.379885496 | 0.00072516 | 0.011287184 |
| 0.535214712 | -3.37971893 | 0.0007256 | 0.011287184 |
| 2.315440188 | 3.379567581 | 0.000726 | 0.011287184 |
| 0.167551576 | 3.379453241 | 0.000726302 | 0.011287184 |
| 0.308750633 | -3.379377471 | 0.000726502 | 0.011287184 |
| 0.108171791 | 3.379373303 | 0.000726513 | 0.011287184 |
| 0.394648629 | 3.379073023 | 0.000727307 | 0.011295203 |
| 0.199277702 | -3.377403378 | 0.000731737 | 0.011359658 |
| 0.2507151 | 3.37686324 | 0.000733175 | 0.011377644 |
| 2.30275102 | 3.37674069 | 0.000733502 | 0.011378371 |
| 0.144275126 | -3.375994082 | 0.000735495 | 0.011404941 |
| 0.337770932 | 3.375878187 | 0.000735805 | 0.011405397 |
| 0.074162398 | -3.374911034 | 0.000738396 | 0.011441192 |
| 0.045408049 | 3.370574223 | 0.000750117 | 0.011618383 |
| 0.091849779 | 3.369881109 | 0.000752006 | 0.01164321 |
| 0.18851661 | -3.369224687 | 0.0007538 | 0.011666533 |
| 0.742818351 | -3.367533689 | 0.000758438 | 0.011733849 |
| 0.486611484 | 3.366878267 | 0.000760242 | 0.011757298 |
| 0.26465857 | -3.366566027 | 0.000761104 | 0.011766141 |
| 0.14703678 | -3.364773895 | 0.000766064 | 0.011838325 |
| 2.319884571 | 3.364635668 | 0.000766448 | 0.011839757 |
| 0.13273158 | -3.363896413 | 0.000768504 | 0.01186693 |
| 0.180571927 | 3.3637934 | 0.000768791 | 0.01186693 |
| 0.11504855 | 3.363403184 | 0.000769878 | 0.011876784 |
| 2.391147551 | -3.363354785 | 0.000770013 | 0.011876784 |
| 0.135143682 | -3.363129561 | 0.000770642 | 0.011881971 |
| 2.343678689 | 3.362399843 | 0.000772682 | 0.011908902 |
| 0.378063569 | -3.362180137 | 0.000773297 | 0.011913866 |
| 0.308199448 | -3.361709453 | 0.000774616 | 0.011929671 |
| 0.08451993 | -3.361367886 | 0.000775574 | 0.011939912 |
| 0.113357669 | -3.360167344 | 0.000778953 | 0.011987381 |
| 2.319138462 | 3.359527371 | 0.000780759 | 0.012010634 |
| 0.27614808 | -3.358853566 | 0.000782665 | 0.012033808 |
| 0.188298304 | -3.358785697 | 0.000782858 | 0.012033808 |
| 0.090554844 | 3.357012281 | 0.000787896 | 0.012106682 |
| 0.099047127 | -3.356320087 | 0.000789871 | 0.012128208 |
| 0.22981981 | -3.35631214 | 0.000789894 | 0.012128208 |
| 0.112415578 | 3.356054083 | 0.000790631 | 0.012134948 |
| 0.351023078 | 3.35586821 | 0.000791163 | 0.012138524 |
| 2.35336329 | -3.354459863 | 0.000795201 | 0.01219588 |
| 0.094211207 | 3.354294951 | 0.000795675 | 0.01219855 |
| 0.435485162 | 3.352319452 | 0.000801375 | 0.012279305 |
| 0.18650481 | 3.352260213 | 0.000801546 | 0.012279305 |

| | | | |
| --- | --- | --- | --- |
| 0.299357432 | 3.351888736 | 0.000802623 | 0.012291161 |
| 0.180962558 | -3.351349363 | 0.000804188 | 0.012310492 |
| 0.508323496 | 3.350970357 | 0.000805289 | 0.012322713 |
| 0.296950294 | 3.350245891 | 0.000807399 | 0.012347529 |
| 2.323263253 | -3.350204802 | 0.000807518 | 0.012347529 |
| 0.091894148 | 3.349855678 | 0.000808537 | 0.012358454 |
| 0.114220243 | 3.348134629 | 0.000813575 | 0.012430787 |
| 0.219854202 | -3.34635451 | 0.000818816 | 0.012506174 |
| 0.059086451 | -3.346186227 | 0.000819313 | 0.012509068 |
| 0.254059082 | 3.344750802 | 0.000823565 | 0.012569264 |
| 0.146699232 | 3.344635094 | 0.000823909 | 0.01256979 |
| 0.172769223 | -3.342909388 | 0.00082905 | 0.012643474 |
| 0.070613284 | -3.342580977 | 0.000830031 | 0.0126534 |
| 0.073182052 | 3.342483475 | 0.000830323 | 0.0126534 |
| 0.166128356 | -3.341749616 | 0.000832521 | 0.012682146 |
| 0.121911759 | 3.341460391 | 0.000833389 | 0.012690611 |
| 2.327592626 | 3.340757183 | 0.000835503 | 0.012718032 |
| 0.087108855 | -3.340564423 | 0.000836083 | 0.012722101 |
| 0.164876524 | -3.339757827 | 0.000838515 | 0.012754333 |
| 0.34265968 | -3.339021817 | 0.00084074 | 0.012782617 |
| 0.204501544 | 3.338865469 | 0.000841213 | 0.012782617 |
| 0.092454938 | 3.33883098 | 0.000841317 | 0.012782617 |
| 1.100355253 | 3.338450755 | 0.00084247 | 0.012795112 |
| 0.430370527 | 3.338351968 | 0.000842769 | 0.012795112 |
| 0.092227562 | 3.337866284 | 0.000844244 | 0.012812713 |
| 0.145724477 | -3.337432676 | 0.000845562 | 0.012827933 |
| 0.17689236 | -3.336205367 | 0.000849304 | 0.012879896 |
| 0.225176802 | -3.33196119 | 0.000862363 | 0.01307306 |
| 2.332113714 | 3.331201802 | 0.000864719 | 0.013099862 |
| 0.116215098 | 3.331183682 | 0.000864775 | 0.013099862 |
| 0.290741432 | -3.329021693 | 0.000871516 | 0.013197059 |
| 2.317796211 | 3.328725471 | 0.000872444 | 0.013206184 |
| 0.125377811 | 3.328593897 | 0.000872856 | 0.013207506 |
| 0.803715696 | -3.326952509 | 0.000878013 | 0.013273418 |
| 0.106233348 | 3.326904474 | 0.000878165 | 0.013273418 |
| 0.068060956 | 3.326896096 | 0.000878191 | 0.013273418 |
| 0.077512874 | 3.326640194 | 0.000878998 | 0.013280675 |
| 0.38054119 | 3.326169763 | 0.000880483 | 0.013298169 |
| 0.087623056 | -3.325674774 | 0.000882048 | 0.013314202 |
| 0.212542355 | -3.325626888 | 0.000882199 | 0.013314202 |
| 0.121965208 | 3.325323074 | 0.000883161 | 0.013323775 |
| 0.119641121 | 3.324977239 | 0.000884258 | 0.013335365 |
| 0.134031743 | -3.324562159 | 0.000885575 | 0.01335028 |
| 2.381332116 | -3.324290891 | 0.000886437 | 0.01335832 |
| 0.335106505 | 3.324017212 | 0.000887307 | 0.013366482 |

| | | | |
|---|---|---|---|
| 0.176695468 | -3.323491623 | 0.000888981 | 0.013386736 |
| 0.378587274 | 3.323082971 | 0.000890284 | 0.013401399 |
| 0.399368861 | 3.322314281 | 0.000892741 | 0.013433403 |
| 0.554946936 | -3.321923668 | 0.000893991 | 0.013447246 |
| 0.243563005 | 3.320708633 | 0.000897892 | 0.013498243 |
| 0.375362909 | -3.320660882 | 0.000898046 | 0.013498243 |
| 0.138524774 | 3.320465489 | 0.000898675 | 0.013502704 |
| 0.505204087 | 3.319980837 | 0.000900236 | 0.01352117 |
| 0.234915949 | -3.319853591 | 0.000900647 | 0.013522339 |
| 0.156266588 | -3.319478821 | 0.000901856 | 0.013535504 |
| 0.422903513 | 3.318894001 | 0.000903747 | 0.013558877 |
| 0.214084892 | -3.318637277 | 0.000904578 | 0.013566341 |
| 0.098795365 | 3.31846468 | 0.000905138 | 0.013569723 |
| 0.118741646 | 3.317712352 | 0.000907579 | 0.013601307 |
| 2.342343953 | -3.316589741 | 0.000911233 | 0.013651038 |
| 0.17209534 | 3.315130505 | 0.000916003 | 0.013717448 |
| 0.798371058 | -3.314995424 | 0.000916446 | 0.013719025 |
| 0.275310647 | 3.314700115 | 0.000917415 | 0.01372689 |
| 0.157664862 | 3.314530367 | 0.000917972 | 0.01372689 |
| 0.060919295 | 3.314526582 | 0.000917985 | 0.01372689 |
| 0.230192414 | 3.313691817 | 0.000920729 | 0.013762872 |
| 0.098006836 | 3.313279439 | 0.000922088 | 0.013778116 |
| 0.198701442 | -3.313071555 | 0.000922774 | 0.013783296 |
| 0.084231048 | -3.312898736 | 0.000923344 | 0.013786751 |
| 0.067044713 | 3.312723024 | 0.000923924 | 0.01379035 |
| 0.075162256 | 3.312458789 | 0.000924797 | 0.013798318 |
| 2.385003612 | -3.311541166 | 0.000927836 | 0.013838573 |
| 0.277088279 | -3.310504634 | 0.000931279 | 0.013881753 |
| 0.109662687 | -3.310464161 | 0.000931414 | 0.013881753 |
| 0.402396979 | -3.310082095 | 0.000932686 | 0.013894544 |
| 2.450474509 | -3.310001258 | 0.000932956 | 0.013894544 |
| 0.158660822 | 3.308861071 | 0.000936763 | 0.013946142 |
| 2.349841702 | 3.308646869 | 0.00093748 | 0.013948764 |
| 0.06443661 | 3.308603448 | 0.000937625 | 0.013948764 |
| 0.19646691 | 3.308164544 | 0.000939096 | 0.013965535 |
| 0.154635001 | -3.307760289 | 0.000940453 | 0.013976952 |
| 0.063719597 | 3.30773088 | 0.000940551 | 0.013976952 |
| 0.10492013 | -3.307532819 | 0.000941217 | 0.01398173 |
| 0.132820964 | 3.306458079 | 0.000944835 | 0.014030349 |
| 0.464805973 | 3.30618708 | 0.000945749 | 0.014034679 |
| 2.391603814 | 3.306167042 | 0.000945817 | 0.014034679 |
| 0.23461913 | -3.30603296 | 0.00094627 | 0.014036274 |
| 0.322128648 | 3.30527525 | 0.000948832 | 0.014067596 |
| 0.171113314 | 3.305172939 | 0.000949178 | 0.014067596 |
| 0.210796888 | -3.305101794 | 0.000949419 | 0.014067596 |

| | | | |
|---|---|---|---|
| 0.082619024 | 3.30498939 | 0.0009498 | 0.014068112 |
| 0.259707894 | 3.304189517 | 0.000952514 | 0.01409949 |
| 2.355931298 | -3.30416073 | 0.000952612 | 0.01409949 |
| 0.522541396 | -3.304001386 | 0.000953154 | 0.014102372 |
| 0.080668986 | -3.303332846 | 0.000955429 | 0.014129446 |
| 0.200404397 | 3.303230267 | 0.000955779 | 0.014129446 |
| 0.074107376 | 3.303157721 | 0.000956026 | 0.014129446 |
| 2.337982448 | -3.30269016 | 0.000957621 | 0.014147881 |
| 0.209098965 | -3.302347921 | 0.000958791 | 0.014160011 |
| 0.260127375 | -3.302177358 | 0.000959374 | 0.01416348 |
| 0.176841196 | 3.300461871 | 0.000965258 | 0.01424518 |
| 0.12553541 | 3.299877591 | 0.00096727 | 0.014269691 |
| 0.053613069 | 3.299059417 | 0.000970094 | 0.014306156 |
| 0.05221536 | 3.298596633 | 0.000971694 | 0.014324564 |
| 0.188390003 | -3.297781273 | 0.00097452 | 0.014361015 |
| 0.283194433 | 3.297544039 | 0.000975344 | 0.014367945 |
| 0.166140144 | 3.297098624 | 0.000976892 | 0.014385538 |
| 0.103229725 | 3.296434471 | 0.000979205 | 0.014412224 |
| 0.183979229 | -3.296374667 | 0.000979413 | 0.014412224 |
| 0.694753555 | 3.2957354 | 0.000981644 | 0.014439831 |
| 0.116469057 | 3.295357738 | 0.000982965 | 0.014454023 |
| 0.442202849 | 3.294205773 | 0.000987002 | 0.014508147 |
| 0.301214623 | 3.293477524 | 0.000989563 | 0.014540525 |
| 0.07619622 | -3.292340645 | 0.000993572 | 0.014594164 |
| 0.095951461 | -3.291691086 | 0.000995869 | 0.014622628 |
| 0.126695725 | 3.291042224 | 0.000998169 | 0.014651107 |
| 0.161471462 | -3.290521493 | 0.001000019 | 0.014672955 |
| 0.20977319 | 3.290077931 | 0.001001596 | 0.0146885 |
| 0.218025511 | 3.290020564 | 0.001001801 | 0.0146885 |
| 0.143306941 | -3.289458633 | 0.001003803 | 0.014712555 |
| 0.164588346 | -3.288735172 | 0.001006387 | 0.014745106 |
| 0.316231623 | 3.28817979 | 0.001008374 | 0.014768904 |
| 0.168321436 | 3.287581317 | 0.00101052 | 0.014795003 |
| 2.361656292 | 3.286631466 | 0.001013934 | 0.014839648 |
| 0.101533171 | 3.285911856 | 0.001016528 | 0.014869021 |
| 0.310408965 | -3.285871796 | 0.001016673 | 0.014869021 |
| 0.559733962 | 3.285623993 | 0.001017567 | 0.01487469 |
| 0.156563894 | -3.28551795 | 0.001017951 | 0.01487469 |
| 0.149314364 | -3.285460585 | 0.001018158 | 0.01487469 |
| 0.147501603 | 3.284509189 | 0.001021602 | 0.014919641 |
| 1.344050169 | 3.283085552 | 0.001026775 | 0.014989809 |
| 2.381269372 | 3.281972745 | 0.001030836 | 0.015043689 |
| 0.187013555 | -3.28022829 | 0.001037231 | 0.015131592 |
| 1.061587081 | 3.28009355 | 0.001037727 | 0.01513339 |
| 0.09669882 | 3.27993053 | 0.001038327 | 0.015136708 |

| | | | |
|---|---|---|---|
| 0.163998668 | 3.278966763 | 0.001041879 | 0.015183053 |
| 0.383799635 | 3.278860236 | 0.001042272 | 0.015183344 |
| 2.374208097 | 3.277985378 | 0.001045508 | 0.015221523 |
| 0.091475103 | -3.277949231 | 0.001045642 | 0.015221523 |
| 0.521570984 | 3.276296913 | 0.001051779 | 0.015305383 |
| 2.367797716 | 3.276077616 | 0.001052596 | 0.015311793 |
| 2.348301727 | 3.275631623 | 0.00105426 | 0.015330301 |
| 0.162891331 | -3.275534383 | 0.001054623 | 0.015330301 |
| 0.159121107 | 3.274935423 | 0.001056861 | 0.01535735 |
| 0.087687693 | 3.274268052 | 0.001059361 | 0.01538817 |
| 0.134073496 | -3.273889899 | 0.001060779 | 0.015403274 |
| 2.420452531 | 3.273270081 | 0.001063108 | 0.015431582 |
| 0.152359939 | -3.272697953 | 0.001065262 | 0.015457331 |
| 0.21453066 | -3.271793113 | 0.001068677 | 0.015501352 |
| 0.259363067 | -3.270988532 | 0.001071723 | 0.015539977 |
| 0.232831276 | -3.270643875 | 0.001073029 | 0.01555338 |
| 2.56717613 | 3.270209305 | 0.001074679 | 0.015571744 |
| 0.181163557 | 3.269840793 | 0.00107608 | 0.015586488 |
| 2.386793582 | 3.26913137 | 0.001078782 | 0.015620057 |
| 0.212082859 | 3.268638424 | 0.001080663 | 0.015641722 |
| 2.44087946 | -3.268131244 | 0.001082602 | 0.015664204 |
| 0.177462673 | -3.26769029 | 0.001084289 | 0.015683046 |
| 1.001311145 | -3.26758083 | 0.001084709 | 0.015683532 |
| 0.068280878 | 3.267197059 | 0.00108618 | 0.015693536 |
| 0.083383339 | 3.267138753 | 0.001086404 | 0.015693536 |
| 0.137162947 | -3.267098486 | 0.001086559 | 0.015693536 |
| 0.524537964 | -3.266573688 | 0.001088575 | 0.015717071 |
| 0.276098842 | -3.26640438 | 0.001089226 | 0.015720889 |
| 0.193069372 | -3.265513184 | 0.001092659 | 0.015764846 |
| 0.212284234 | -3.264993091 | 0.001094667 | 0.015787239 |
| 0.155529405 | 3.264910222 | 0.001094988 | 0.015787239 |
| 0.198830185 | 3.263588253 | 0.001100109 | 0.015855455 |
| 2.403682776 | -3.263394179 | 0.001100863 | 0.015860695 |
| 2.374404566 | 3.262729772 | 0.001103447 | 0.015885156 |
| 2.427304437 | -3.262678097 | 0.001103648 | 0.015885156 |
| 0.512522843 | 3.262617901 | 0.001103882 | 0.015885156 |
| 0.475802913 | -3.262556023 | 0.001104123 | 0.015885156 |
| 0.463552274 | 3.262399971 | 0.001104732 | 0.015888282 |
| 0.055220759 | 3.262010356 | 0.001106251 | 0.01590451 |
| 0.125184285 | -3.261628094 | 0.001107744 | 0.015920341 |
| 2.360386926 | -3.260661756 | 0.001111525 | 0.015967719 |
| 0.075609809 | -3.260585158 | 0.001111826 | 0.015967719 |
| 0.067880113 | 3.259562965 | 0.00111584 | 0.016019713 |
| 0.11123859 | 3.259028924 | 0.001117943 | 0.016044234 |
| 0.168377593 | -3.258836174 | 0.001118702 | 0.016049473 |

| | | | |
|---|---|---|---|
| 2.361855984 | -3.258646501 | 0.001119451 | 0.016054541 |
| 0.109541755 | 3.256964102 | 0.001126107 | 0.016142478 |
| 0.34216948 | -3.256896141 | 0.001126376 | 0.016142478 |
| 0.121487793 | 3.256127768 | 0.001129429 | 0.016180525 |
| 0.249782523 | 3.255928518 | 0.001130222 | 0.016186181 |
| 0.122168908 | -3.253918529 | 0.001138249 | 0.0162954 |
| 0.411560935 | 3.252337977 | 0.001144598 | 0.016379843 |
| 2.360463683 | -3.252249824 | 0.001144953 | 0.016379843 |
| 0.111286031 | -3.250734094 | 0.001151075 | 0.016461622 |
| 2.370180614 | -3.250393046 | 0.001152456 | 0.016475584 |
| 0.423142118 | 3.250077391 | 0.001153736 | 0.016488085 |
| 0.186763688 | -3.248616737 | 0.001159676 | 0.016562553 |
| 0.176120128 | -3.248595769 | 0.001159762 | 0.016562553 |
| 0.124875655 | 3.24824479 | 0.001161193 | 0.016577175 |
| 0.813449439 | 3.247718749 | 0.001163342 | 0.016602022 |
| 1.181682782 | 3.246901789 | 0.001166686 | 0.016643907 |
| 0.088689653 | 3.246155919 | 0.001169748 | 0.016681724 |
| 0.654870399 | -3.245758495 | 0.001171382 | 0.016699171 |
| 0.169092531 | 3.24528142 | 0.001173346 | 0.016721312 |
| 0.268829392 | -3.244711743 | 0.001175696 | 0.016748927 |
| 0.466308304 | -3.243928592 | 0.001178933 | 0.016789162 |
| 0.238859765 | -3.243696621 | 0.001179893 | 0.016796956 |
| 0.123808938 | 3.241400712 | 0.001189439 | 0.016926914 |
| 0.314488807 | 3.241257815 | 0.001190035 | 0.016929477 |
| 0.124653196 | -3.240983725 | 0.00119118 | 0.016939836 |
| 2.402308033 | 3.240834649 | 0.001191803 | 0.01694277 |
| 0.473563184 | 3.239502259 | 0.001197385 | 0.017016179 |
| 0.691610696 | -3.237969885 | 0.001203835 | 0.017101862 |
| 0.298475579 | 3.237621373 | 0.001205307 | 0.017116785 |
| 0.245597472 | 3.236825883 | 0.001208671 | 0.017158575 |
| 0.372984876 | -3.236561738 | 0.001209791 | 0.017168469 |
| 0.17724159 | -3.23620335 | 0.001211311 | 0.017184042 |
| 0.153814052 | 3.235357875 | 0.001214904 | 0.017229001 |
| 0.216768381 | 3.234711961 | 0.001217655 | 0.017262001 |
| 0.136416593 | -3.234529829 | 0.001218432 | 0.017266994 |
| 2.383366117 | 3.233786532 | 0.001221607 | 0.017305961 |
| 2.391476959 | -3.23348184 | 0.001222911 | 0.017316941 |
| 0.125760478 | 3.233406389 | 0.001223234 | 0.017316941 |
| 0.189460179 | -3.232816606 | 0.001225762 | 0.01734669 |
| 0.115204455 | -3.232663656 | 0.001226419 | 0.017349941 |
| 0.075805933 | 3.231106374 | 0.00123312 | 0.017438681 |
| 0.126959906 | -3.229818568 | 0.001238688 | 0.017511327 |
| 0.395153098 | -3.229505532 | 0.001240045 | 0.017521376 |
| 0.160195119 | -3.229455759 | 0.001240261 | 0.017521376 |
| 0.213054916 | -3.228415487 | 0.00124478 | 0.017579117 |

| | | | |
|---|---|---|---|
| 0.200231196 | 3.227166037 | 0.001250229 | 0.017649933 |
| 2.398453465 | -3.226813882 | 0.001251769 | 0.017665535 |
| 0.139116646 | -3.225749502 | 0.001256433 | 0.017725205 |
| 0.172158879 | -3.224475436 | 0.001262037 | 0.01779809 |
| 0.374766854 | -3.224087917 | 0.001263746 | 0.017816013 |
| 0.13447195 | -3.223256156 | 0.001267422 | 0.017861638 |
| 0.546360036 | -3.22304671 | 0.001268349 | 0.01786851 |
| 0.470596914 | 3.222718214 | 0.001269804 | 0.017882817 |
| 0.321449209 | 3.222516796 | 0.001270697 | 0.017888924 |
| 2.359814735 | 3.222422005 | 0.001271118 | 0.017888924 |
| 0.403179255 | -3.221935492 | 0.001273278 | 0.017913127 |
| 2.354123119 | 3.221819278 | 0.001273795 | 0.017914195 |
| 0.220298869 | -3.220156622 | 0.001281206 | 0.018010277 |
| 2.363374504 | 3.220088021 | 0.001281512 | 0.018010277 |
| 0.219980189 | -3.219799606 | 0.001282802 | 0.018022176 |
| 0.097344663 | -3.218805999 | 0.001287255 | 0.018073353 |
| 0.289452804 | -3.218788477 | 0.001287334 | 0.018073353 |
| 2.415713407 | -3.218686863 | 0.00128779 | 0.018073517 |
| 0.103232975 | -3.218422942 | 0.001288976 | 0.018083915 |
| 0.217341359 | -3.218181964 | 0.001290059 | 0.018092873 |
| 2.386322107 | -3.217186069 | 0.001294546 | 0.018145298 |
| 0.534644109 | -3.217154169 | 0.00129469 | 0.018145298 |
| 0.480730867 | -3.216931602 | 0.001295695 | 0.018153122 |
| 0.127089966 | 3.215095615 | 0.001304011 | 0.018263338 |
| 0.285002587 | -3.214899857 | 0.0013049 | 0.018269504 |
| 0.122504446 | 3.214387036 | 0.001307233 | 0.018295868 |
| 0.172090218 | -3.213663093 | 0.001310533 | 0.018335743 |
| 0.442094346 | -3.211811188 | 0.00131901 | 0.018447995 |
| 0.84540944 | -3.211403095 | 0.001320885 | 0.018465861 |
| 0.281442491 | -3.211335462 | 0.001321196 | 0.018465861 |
| 0.07353371 | -3.210850502 | 0.001323428 | 0.018490695 |
| 1.441936373 | 3.21068205 | 0.001324204 | 0.01849518 |
| 0.15368455 | -3.210301746 | 0.001325957 | 0.01851331 |
| 1.123994364 | 3.209196493 | 0.001331065 | 0.018578249 |
| 0.136624931 | -3.208613129 | 0.001333768 | 0.018609592 |
| 0.10203811 | 3.208328204 | 0.00133509 | 0.018621649 |
| 0.083748004 | 3.207474221 | 0.001339061 | 0.018670619 |
| 0.3947233 | -3.207283748 | 0.001339948 | 0.018676582 |
| 2.394169802 | 3.207119428 | 0.001340713 | 0.018679462 |
| 0.119907696 | -3.207004859 | 0.001341247 | 0.018679462 |
| 2.394589553 | -3.206943686 | 0.001341533 | 0.018679462 |
| 2.381076148 | 3.206728829 | 0.001342535 | 0.018687019 |
| 0.877407901 | 3.206542579 | 0.001343404 | 0.01869272 |
| 0.375150915 | -3.206301294 | 0.001344531 | 0.018702002 |
| 0.325457531 | 3.206102183 | 0.001345462 | 0.018703255 |

| | | | |
| --- | --- | --- | --- |
| 0.117893711 | 3.206085214 | 0.001345541 | 0.018703255 |
| 0.14365482 | -3.205659387 | 0.001347534 | 0.018724551 |
| 0.164223007 | 3.205425356 | 0.00134863 | 0.018733381 |
| 0.077774322 | -3.204427973 | 0.001353311 | 0.018791987 |
| 0.152479017 | -3.202775479 | 0.001361101 | 0.018893692 |
| 0.259226761 | -3.201624539 | 0.00136655 | 0.018962302 |
| 0.113932459 | 3.201534731 | 0.001366976 | 0.018962302 |
| 0.98230009 | 3.201091408 | 0.001369081 | 0.018985025 |
| 0.128124995 | -3.200948357 | 0.001369761 | 0.018987976 |
| 0.179355855 | -3.199792238 | 0.001375267 | 0.01905594 |
| 0.260076057 | 3.199722227 | 0.001375601 | 0.01905594 |
| 0.346882477 | -3.199518799 | 0.001376572 | 0.019062898 |
| 0.123837649 | -3.199007153 | 0.001379017 | 0.01909026 |
| 0.278066362 | -3.198818378 | 0.001379921 | 0.019093602 |
| 2.346648788 | 3.198760415 | 0.001380198 | 0.019093602 |
| 0.101256074 | 3.1982854 | 0.001382474 | 0.019118579 |
| 0.113931542 | -3.197092253 | 0.001388205 | 0.019191312 |
| 0.708694241 | 3.196910814 | 0.001389079 | 0.01919686 |
| 2.42185319 | 3.196121039 | 0.001392887 | 0.019242945 |
| 2.400170348 | 3.192088381 | 0.001412481 | 0.019507016 |
| 0.306823764 | 3.19129493 | 0.001416366 | 0.019554029 |
| 0.19024666 | -3.190659475 | 0.001419485 | 0.019590432 |
| 0.372535602 | 3.190315628 | 0.001421175 | 0.019607102 |
| 0.213408669 | -3.189054478 | 0.00142739 | 0.019686164 |
| 0.115365989 | 3.188823254 | 0.001428532 | 0.019695236 |
| 0.465250132 | -3.188692755 | 0.001429177 | 0.019697449 |
| 0.559200969 | 3.188104328 | 0.001432089 | 0.01973089 |
| 0.105977527 | -3.188000316 | 0.001432604 | 0.019731303 |
| 0.101034467 | 3.187823637 | 0.001433479 | 0.019736676 |
| 0.370620463 | 3.187026903 | 0.001437434 | 0.019784426 |
| 0.322419695 | 3.186576859 | 0.001439672 | 0.019808527 |
| 2.362499166 | 3.186254173 | 0.001441279 | 0.019823927 |
| 0.415258336 | -3.186066238 | 0.001442216 | 0.019830101 |
| 0.111647186 | 3.185920386 | 0.001442943 | 0.019833393 |
| 0.408866648 | 3.185734188 | 0.001443872 | 0.019839454 |
| 0.082800871 | -3.185424449 | 0.001445418 | 0.019848427 |
| 0.266311543 | 3.185407847 | 0.001445501 | 0.019848427 |
| 0.412198904 | 3.184743056 | 0.001448826 | 0.01988736 |
| 0.091104563 | 3.184324422 | 0.001450923 | 0.019908915 |
| 0.086494627 | 3.184176629 | 0.001451664 | 0.019908915 |
| 0.086116621 | 3.184136541 | 0.001451865 | 0.019908915 |
| 0.205949886 | -3.183601322 | 0.001454552 | 0.019939034 |
| 0.06563729 | -3.182351322 | 0.001460845 | 0.020018549 |
| 0.208534942 | 3.18008157 | 0.001472336 | 0.020169218 |
| 0.104936816 | 3.178462875 | 0.001480582 | 0.020275343 |

| | | | |
|---|---|---|---|
| 0.104423859 | -3.178064621 | 0.001482617 | 0.020288908 |
| 0.226124526 | -3.178017758 | 0.001482857 | 0.020288908 |
| 0.171117007 | -3.177976171 | 0.001483069 | 0.020288908 |
| 0.157682635 | 3.177320474 | 0.001486427 | 0.020328 |
| 2.416552611 | 3.177197742 | 0.001487056 | 0.020329766 |
| 0.164912088 | -3.176719421 | 0.001489511 | 0.020356479 |
| 0.235702277 | -3.176184497 | 0.00149226 | 0.020387202 |
| 0.616341451 | -3.175938616 | 0.001493526 | 0.020389826 |
| 0.132356054 | -3.175896327 | 0.001493743 | 0.020389826 |
| 0.086583417 | 3.175854872 | 0.001493957 | 0.020389826 |
| 0.153897902 | 3.17574103 | 0.001494543 | 0.020390984 |
| 0.133045498 | -3.175584321 | 0.001495351 | 0.020395157 |
| 2.240541746 | 3.174494644 | 0.001500977 | 0.020462735 |
| 0.074606789 | -3.174429824 | 0.001501312 | 0.020462735 |
| 0.066647065 | 3.172425927 | 0.001511711 | 0.020597571 |
| 0.542052308 | -3.172195795 | 0.00151291 | 0.020606996 |
| 0.409534806 | -3.171955999 | 0.001514159 | 0.020611547 |
| 2.393976078 | 3.171937153 | 0.001514258 | 0.020611547 |
| 0.217796649 | -3.171651817 | 0.001515746 | 0.020624902 |
| 0.562173947 | -3.170909767 | 0.001519623 | 0.02066435 |
| 2.40091386 | -3.170902435 | 0.001519662 | 0.02066435 |
| 0.123471905 | 3.170364899 | 0.001522476 | 0.020686386 |
| 0.092082753 | 3.170351152 | 0.001522548 | 0.020686386 |
| 0.152658633 | -3.170250477 | 0.001523076 | 0.020686386 |
| 0.343680444 | -3.170204388 | 0.001523317 | 0.020686386 |
| 0.145425031 | -3.169812928 | 0.001525371 | 0.020707358 |
| 0.092342024 | -3.16956995 | 0.001526647 | 0.020717762 |
| 0.158188283 | 3.168968665 | 0.001529809 | 0.020753743 |
| 0.10224982 | -3.168435165 | 0.001532619 | 0.020784935 |
| 0.869792464 | 3.165811604 | 0.001546509 | 0.020966313 |
| 0.23747712 | -3.165649878 | 0.001547369 | 0.020970979 |
| 0.175629648 | -3.165031817 | 0.00155066 | 0.021008574 |
| 0.32534645 | 3.164692288 | 0.00155247 | 0.021020828 |
| 0.064948999 | -3.164668292 | 0.001552598 | 0.021020828 |
| 0.188847697 | 3.163164799 | 0.00156064 | 0.021122665 |
| 0.062697136 | 3.162497651 | 0.00156422 | 0.02115809 |
| 0.203448706 | -3.162483178 | 0.001564298 | 0.02115809 |
| 0.687806542 | 3.162082223 | 0.001566453 | 0.021180199 |
| 2.396313085 | 3.161984799 | 0.001566977 | 0.021180242 |
| 0.163108401 | 3.160620779 | 0.001574333 | 0.021271327 |
| 0.327667666 | -3.160541345 | 0.001574763 | 0.021271327 |
| 0.091992237 | 3.160346983 | 0.001575814 | 0.021278454 |
| 0.165696382 | 3.159763803 | 0.001578971 | 0.02131401 |
| 0.157239614 | 3.159143078 | 0.001582338 | 0.021345534 |
| 0.126971857 | 3.159139692 | 0.001582356 | 0.021345534 |

| | | | |
|---|---|---|---|
| 0.30153877 | -3.158628885 | 0.001585132 | 0.021375886 |
| 0.24811817 | 3.158512255 | 0.001585766 | 0.021377351 |
| 0.085984514 | 3.158377029 | 0.001586502 | 0.021380182 |
| 0.313488294 | -3.158226704 | 0.001587321 | 0.021384123 |
| 0.117889985 | 3.15738903 | 0.001591888 | 0.021438552 |
| 0.14644088 | 3.156249648 | 0.00159812 | 0.021515354 |
| 0.375159413 | 3.155409371 | 0.001602731 | 0.02157028 |
| 0.0758843 | 3.15444215 | 0.001608053 | 0.021634745 |
| 0.073590921 | -3.154216501 | 0.001609297 | 0.021644319 |
| 0.107869464 | -3.153492434 | 0.001613294 | 0.02169091 |
| 0.079899656 | 3.152793536 | 0.001617161 | 0.021735719 |
| 0.085668643 | -3.152669495 | 0.001617849 | 0.02173777 |
| 0.065899353 | 3.151130514 | 0.001626398 | 0.021845421 |
| 0.126817809 | -3.149906259 | 0.001633229 | 0.021929923 |
| 0.528018584 | 3.149769044 | 0.001633996 | 0.021932982 |
| 0.112046956 | 3.149573041 | 0.001635092 | 0.021940456 |
| 0.153057381 | -3.149264045 | 0.001636822 | 0.021956424 |
| 0.636558902 | 3.148866975 | 0.001639048 | 0.021979026 |
| 0.247824112 | 3.148117988 | 0.001643254 | 0.022022389 |
| 0.380997129 | -3.14809818 | 0.001643365 | 0.022022389 |
| 0.437224037 | 3.147654477 | 0.001645861 | 0.022048574 |
| 0.174070141 | -3.14731023 | 0.0016478 | 0.022067281 |
| 2.410388165 | 3.146232999 | 0.001653882 | 0.022141433 |
| 0.24263664 | 3.145508644 | 0.001657983 | 0.022189029 |
| 0.237842064 | -3.144956158 | 0.001661117 | 0.02222366 |
| 0.078446747 | 3.144836408 | 0.001661797 | 0.022225445 |
| 0.147173485 | 3.144512964 | 0.001663635 | 0.022242712 |
| 2.378532692 | 3.14355475 | 0.001669092 | 0.022308329 |
| 0.244925701 | 3.142821549 | 0.001673278 | 0.022356638 |
| 2.387261987 | 3.142729219 | 0.001673806 | 0.022356638 |
| 2.414599117 | -3.141567463 | 0.001680461 | 0.022429885 |
| 0.242037391 | 3.141520323 | 0.001680731 | 0.022429885 |
| 0.126433329 | 3.14148312 | 0.001680945 | 0.022429885 |
| 0.107195812 | 3.141364944 | 0.001681623 | 0.022431577 |
| 0.180298195 | -3.141148098 | 0.001682869 | 0.02244083 |
| 0.338737837 | -3.141007071 | 0.00168368 | 0.022444278 |
| 0.214395007 | -3.140781716 | 0.001684976 | 0.022454192 |
| 0.374890246 | -3.140679832 | 0.001685562 | 0.022454645 |
| 1.383518579 | 3.138894326 | 0.001695866 | 0.022584513 |
| 0.688715323 | 3.138697678 | 0.001697004 | 0.022592273 |
| 0.328221388 | -3.138346008 | 0.001699042 | 0.022611994 |
| 0.29876809 | -3.137904666 | 0.001701602 | 0.022638658 |
| 0.15541496 | -3.137101319 | 0.001706272 | 0.022693355 |
| 0.030367355 | -3.136654814 | 0.001708872 | 0.022720508 |
| 0.162634359 | 3.136503747 | 0.001709753 | 0.022724785 |

| | | | |
|---|---|---|---|
| 0.270102739 | 3.135843023 | 0.001713609 | 0.0227686 |
| 0.376860879 | 3.135659716 | 0.00171468 | 0.022775391 |
| 0.171462699 | -3.134839921 | 0.001719479 | 0.022831673 |
| 0.03705947 | 3.134006862 | 0.001724368 | 0.022889116 |
| 0.247423746 | -3.132456634 | 0.0017335 | 0.023002825 |
| 0.214428987 | 3.132204963 | 0.001734987 | 0.023015042 |
| 2.414941678 | -3.131202542 | 0.00174092 | 0.023086218 |
| 0.131888652 | 3.130503643 | 0.001745068 | 0.023128767 |
| 0.507754614 | 3.13047025 | 0.001745267 | 0.023128767 |
| 0.402003623 | -3.130043263 | 0.001747806 | 0.023154865 |
| 0.518165448 | -3.129803854 | 0.001749231 | 0.023166195 |
| 0.239268583 | 3.129699619 | 0.001749851 | 0.02316687 |
| 0.348246405 | -3.129018289 | 0.001753914 | 0.023213096 |
| 0.17044281 | 3.127791774 | 0.001761249 | 0.023302592 |
| 2.438242449 | -3.127433005 | 0.0017634 | 0.023323461 |
| 0.526494627 | -3.12616441 | 0.001771025 | 0.023416695 |
| 0.140193427 | 3.125896428 | 0.00177264 | 0.023430424 |
| 2.411660745 | -3.125678779 | 0.001773952 | 0.02344015 |
| 0.347933478 | -3.125350001 | 0.001775936 | 0.023458744 |
| 0.207804201 | 3.124302647 | 0.00178227 | 0.023534767 |
| 0.378804787 | -3.124001147 | 0.001784098 | 0.023551247 |
| 0.060201074 | -3.122193087 | 0.001795092 | 0.023688684 |
| 0.270457456 | -3.121855201 | 0.001797153 | 0.023708193 |
| 0.090321385 | 3.121209979 | 0.001801096 | 0.023752496 |
| 0.115216877 | -3.121098927 | 0.001801775 | 0.02375375 |
| 0.265081706 | 3.12090255 | 0.001802977 | 0.023761891 |
| 1.126644363 | 3.120571802 | 0.001805003 | 0.023780884 |
| 0.220290657 | 3.120280757 | 0.001806787 | 0.023796684 |
| 0.46123589 | 3.120093722 | 0.001807935 | 0.023804088 |
| 0.193042805 | -3.119478403 | 0.001811715 | 0.02384614 |
| 0.329302406 | -3.119134671 | 0.00181383 | 0.023866251 |
| 0.226558415 | 3.118421623 | 0.001818225 | 0.023915244 |
| 0.15011003 | 3.118339736 | 0.00181873 | 0.023915244 |
| 2.424664502 | 3.118122466 | 0.001820072 | 0.023925144 |
| 0.147486868 | 3.118025443 | 0.001820671 | 0.023925286 |
| 0.111566275 | -3.116675474 | 0.001829028 | 0.02402734 |
| 0.169354766 | -3.116419768 | 0.001830615 | 0.02404042 |
| 0.100020884 | 3.114939104 | 0.001839829 | 0.024153621 |
| 1.47783417 | -3.11478869 | 0.001840767 | 0.024158139 |
| 0.094057102 | 3.114163741 | 0.001844671 | 0.024201558 |
| 0.258056693 | 3.114063952 | 0.001845295 | 0.024201935 |
| 0.417072443 | 3.113722076 | 0.001847434 | 0.02422218 |
| 0.077554164 | 3.112815069 | 0.001853121 | 0.024288908 |
| 0.294443543 | -3.112714997 | 0.001853749 | 0.024289314 |
| 0.293571365 | 3.112466301 | 0.001855312 | 0.024301956 |

| | | | |
|---|---|---|---|
| 0.099116647 | -3.111865567 | 0.001859091 | 0.024343619 |
| 0.565267827 | 3.111506881 | 0.001861351 | 0.024365365 |
| 0.442511313 | -3.111186932 | 0.001863369 | 0.024383931 |
| 0.157543166 | 3.110858971 | 0.00186544 | 0.024403173 |
| 0.587462274 | -3.110633263 | 0.001866866 | 0.024413977 |
| 2.428444617 | -3.109859599 | 0.001871763 | 0.02447014 |
| 0.111719264 | 3.109151914 | 0.001876252 | 0.024520946 |
| 0.088553843 | 3.108847819 | 0.001878184 | 0.024537144 |
| 1.135212626 | 3.108766916 | 0.001878699 | 0.024537144 |
| 0.23494039 | 3.108430373 | 0.00188084 | 0.024557218 |
| 0.569050915 | -3.107634649 | 0.001885911 | 0.024615522 |
| 0.10714568 | -3.107203988 | 0.00188866 | 0.024643501 |
| 0.652042295 | 3.105595477 | 0.001898963 | 0.024769984 |
| 0.120620905 | 3.104242637 | 0.001907668 | 0.024858505 |
| 0.426517998 | -3.10418709 | 0.001908026 | 0.024858505 |
| 2.404439439 | 3.10416113 | 0.001908194 | 0.024858505 |
| 0.240382967 | -3.104160931 | 0.001908195 | 0.024858505 |
| 0.112149953 | -3.104063271 | 0.001908825 | 0.024858747 |
| 1.248499561 | -3.103603849 | 0.001911791 | 0.024889404 |
| 0.340265065 | -3.102480952 | 0.001919059 | 0.024976024 |
| 0.26087824 | -3.101294688 | 0.001926764 | 0.025068283 |
| 0.2154367 | 3.101116667 | 0.001927923 | 0.025075336 |
| 0.317787746 | -3.100929839 | 0.00192914 | 0.025083138 |
| 0.163724506 | 3.100345112 | 0.001932953 | 0.025124679 |
| 0.101917623 | -3.10021304 | 0.001933815 | 0.025127852 |
| 0.337794299 | 3.100046704 | 0.001934901 | 0.025133935 |
| 0.083664293 | -3.098953965 | 0.001942052 | 0.025211427 |
| 2.426955658 | -3.098945557 | 0.001942107 | 0.025211427 |
| 0.416668465 | -3.098430985 | 0.001945483 | 0.025244249 |
| 0.362742806 | -3.098370914 | 0.001945877 | 0.025244249 |
| 0.297527648 | -3.095851062 | 0.001962489 | 0.025451637 |
| 1.368864547 | -3.095010271 | 0.001968061 | 0.025508151 |
| 0.077764508 | 3.095004146 | 0.001968101 | 0.025508151 |
| 0.091500873 | 3.094454834 | 0.00197175 | 0.025539337 |
| 0.118237801 | 3.094452661 | 0.001971764 | 0.025539337 |
| 0.221319419 | -3.094101272 | 0.001974101 | 0.025561463 |
| 0.191236037 | -3.093929968 | 0.001975241 | 0.025568084 |
| 0.124403011 | 3.093542728 | 0.001977821 | 0.025593327 |
| 0.085415638 | 3.09325553 | 0.001979736 | 0.025609959 |
| 2.43692693 | -3.092807003 | 0.00198273 | 0.025640538 |
| 0.215496802 | -3.092628173 | 0.001983925 | 0.025647834 |
| 0.328001312 | 3.09213013 | 0.001987257 | 0.02568274 |
| 0.121357813 | 3.091782946 | 0.001989583 | 0.025694596 |
| 0.453387237 | 3.091747585 | 0.00198982 | 0.025694596 |
| 0.297771771 | -3.091710185 | 0.00199007 | 0.025694596 |

| | | | |
| --- | --- | --- | --- |
| 2.434285716 | 3.091281191 | 0.001992948 | 0.025723582 |
| 1.26028842 | -3.089992368 | 0.002001616 | 0.025827267 |
| 0.152736441 | -3.089634676 | 0.002004028 | 0.025850184 |
| 0.184364058 | -3.089313789 | 0.002006194 | 0.025869916 |
| 0.260642567 | -3.087778243 | 0.002016589 | 0.025995711 |
| 0.243726858 | 3.087420949 | 0.002019015 | 0.026018731 |
| 0.102797432 | 3.087175005 | 0.002020686 | 0.026032018 |
| 0.187226194 | 3.086589811 | 0.002024668 | 0.026074618 |
| 0.167648869 | 3.086500615 | 0.002025275 | 0.026074618 |
| 1.343704936 | -3.086316694 | 0.002026529 | 0.026082494 |
| 0.145256309 | 3.085718629 | 0.002030609 | 0.02612249 |
| 0.155412747 | 3.085672893 | 0.002030921 | 0.02612249 |
| 0.220241302 | -3.085549656 | 0.002031763 | 0.026125053 |
| 2.417953444 | 3.084913337 | 0.002036115 | 0.026172732 |
| 0.171403148 | -3.084800638 | 0.002036886 | 0.026174376 |
| 0.215610624 | -3.084216714 | 0.002040889 | 0.026217521 |
| 0.089035894 | -3.083945495 | 0.00204275 | 0.026224969 |
| 0.140036513 | -3.08387069 | 0.002043264 | 0.026224969 |
| 0.335101571 | -3.083850353 | 0.002043404 | 0.026224969 |
| 0.065316059 | 3.083411691 | 0.002046418 | 0.026255373 |
| 0.116645539 | -3.083240858 | 0.002047594 | 0.026262164 |
| 0.38870944 | -3.083063398 | 0.002048815 | 0.026269543 |
| 0.217922572 | -3.082871674 | 0.002050135 | 0.026276793 |
| 0.090946478 | -3.082793635 | 0.002050673 | 0.026276793 |
| 0.277257259 | -3.081564998 | 0.002059155 | 0.026377168 |
| 0.254257494 | -3.080581045 | 0.002065971 | 0.026456144 |
| 2.439270676 | -3.08044651 | 0.002066905 | 0.026459765 |
| 0.198617757 | -3.079397685 | 0.002074196 | 0.026544747 |
| 3.169750676 | -3.078807326 | 0.00207831 | 0.026587248 |
| 2.453945774 | -3.078733587 | 0.002078825 | 0.026587248 |
| 0.106116111 | 3.078194112 | 0.002082592 | 0.026627054 |
| 0.060301093 | 3.077948859 | 0.002084307 | 0.026637993 |
| 0.290799242 | -3.077838413 | 0.002085079 | 0.026637993 |
| 0.235380942 | -3.077790704 | 0.002085413 | 0.026637993 |
| 2.410217951 | 3.07717124 | 0.002089752 | 0.026685032 |
| 2.479693267 | 3.076662357 | 0.002093323 | 0.026722234 |
| 0.060554444 | -3.075768827 | 0.002099606 | 0.026794026 |
| 0.605325727 | -3.075113128 | 0.002104227 | 0.026844578 |
| 0.110256018 | 3.075016531 | 0.002104909 | 0.026844851 |
| 0.194360156 | -3.073963523 | 0.002112353 | 0.026931336 |
| 2.42710463 | -3.073869753 | 0.002113017 | 0.026931357 |
| 0.121253229 | 3.073513742 | 0.002115539 | 0.026955062 |
| 0.571934263 | -3.072437279 | 0.002123184 | 0.027037219 |
| 0.528668976 | 3.072418583 | 0.002123317 | 0.027037219 |
| 0.252288463 | -3.072307071 | 0.002124111 | 0.027038855 |

| | | | |
| --- | --- | --- | --- |
| 0.358607006 | 3.072192215 | 0.002124928 | 0.027040795 |
| 0.247078361 | -3.072019317 | 0.00212616 | 0.027047997 |
| 0.538022408 | -3.071329439 | 0.002131079 | 0.027099618 |
| 0.143208941 | 3.071263369 | 0.00213155 | 0.027099618 |
| 0.088636169 | -3.069652737 | 0.002143078 | 0.027237656 |
| 0.841814923 | -3.069470565 | 0.002144385 | 0.027238741 |
| 0.169254861 | 3.069454156 | 0.002144503 | 0.027238741 |
| 0.153650922 | -3.069026695 | 0.002147574 | 0.027269227 |
| 0.19989231 | 3.068763691 | 0.002149465 | 0.027276475 |
| 0.131912448 | -3.06876075 | 0.002149487 | 0.027276475 |
| 0.269749747 | 3.068663843 | 0.002150184 | 0.02727681 |
| 0.44741843 | -3.067806399 | 0.002156363 | 0.027344107 |
| 0.224692307 | 3.067741113 | 0.002156834 | 0.027344107 |
| 3.171973252 | -3.067339658 | 0.002159733 | 0.027372326 |
| 0.178472112 | -3.066591495 | 0.002165145 | 0.027432371 |
| 2.519886849 | 3.06639325 | 0.002166582 | 0.027442017 |
| 2.432109025 | -3.066152159 | 0.002168329 | 0.027455601 |
| 0.141397832 | 3.065051087 | 0.002176328 | 0.027548304 |
| 0.107770219 | 3.064952038 | 0.002177049 | 0.027548852 |
| 2.445163116 | -3.064573323 | 0.002179807 | 0.027573704 |
| 0.514416911 | -3.064496209 | 0.002180369 | 0.027573704 |
| 0.074631439 | -3.063712413 | 0.00218609 | 0.027637446 |
| 0.177432138 | -3.063468069 | 0.002187876 | 0.027651428 |
| 0.663080426 | 3.0633273 | 0.002188905 | 0.027655843 |
| 0.274459142 | 3.062446389 | 0.002195358 | 0.027720235 |
| 0.096932787 | -3.062445405 | 0.002195365 | 0.027720235 |
| 0.241972762 | -3.06225624 | 0.002196753 | 0.027729149 |
| 0.257420231 | -3.061829378 | 0.002199888 | 0.027759814 |
| 0.127284133 | -3.061739595 | 0.002200548 | 0.027759814 |
| 0.100002789 | 3.061109242 | 0.002205186 | 0.027809696 |
| 0.21863281 | 3.060919325 | 0.002206585 | 0.027818713 |
| 2.428775521 | 3.060623301 | 0.002208768 | 0.027837597 |
| 0.07751563 | 3.060128111 | 0.002212423 | 0.027875026 |
| 0.098527853 | 3.059910611 | 0.002214031 | 0.027886635 |
| 0.557390923 | -3.059400792 | 0.002217802 | 0.027925489 |
| 0.268648821 | 3.059260883 | 0.002218838 | 0.027929886 |
| 3.170636301 | -3.059109265 | 0.002219962 | 0.027935376 |
| 2.420714069 | 3.058990124 | 0.002220845 | 0.027937842 |
| 2.429539828 | 3.05860452 | 0.002223705 | 0.02796517 |
| 0.472824626 | -3.057660346 | 0.002230723 | 0.028036992 |
| 0.553756057 | -3.057650601 | 0.002230795 | 0.028036992 |
| 0.098030427 | 3.057505405 | 0.002231876 | 0.02804191 |
| 2.431043292 | 3.057094969 | 0.002234935 | 0.028071662 |
| 0.413062783 | -3.056865497 | 0.002236646 | 0.028082289 |
| 2.459344535 | -3.056796363 | 0.002237162 | 0.028082289 |

| | | | |
|---|---|---|---|
| 0.806587372 | 3.05651405 | 0.00223927 | 0.028100072 |
| 0.373876696 | -3.056182584 | 0.002241747 | 0.028122477 |
| 0.497410269 | 3.055053948 | 0.0022502 | 0.028219818 |
| 0.095872133 | 3.054865197 | 0.002251617 | 0.028228876 |
| 0.181359708 | -3.053945876 | 0.002258528 | 0.028306794 |
| 0.886735997 | -3.053611767 | 0.002261045 | 0.028326514 |
| 2.449716003 | 3.053552027 | 0.002261495 | 0.028326514 |
| 0.145499278 | 3.053174055 | 0.002264346 | 0.028353484 |
| 0.191219969 | -3.05295697 | 0.002265984 | 0.028365268 |
| 0.160024328 | -3.052792312 | 0.002267228 | 0.0283721 |
| 0.924241118 | 3.051991882 | 0.002273282 | 0.028432374 |
| 0.359731976 | -3.051970676 | 0.002273443 | 0.028432374 |
| 0.266236841 | -3.051545487 | 0.002276666 | 0.028463919 |
| 0.170260187 | -3.051120005 | 0.002279894 | 0.028495525 |
| 0.563666267 | 3.050956744 | 0.002281134 | 0.028502262 |
| 0.34704449 | -3.050504471 | 0.002284573 | 0.028536455 |
| 0.090867407 | -3.049855593 | 0.002289514 | 0.028589395 |
| 1.24795737 | -3.048976375 | 0.002296225 | 0.028661519 |
| 1.421761535 | 3.048914283 | 0.0022967 | 0.028661519 |
| 0.573543288 | 3.048781602 | 0.002297715 | 0.028665381 |
| 0.259045924 | -3.048551603 | 0.002299474 | 0.028678534 |
| 0.230341524 | -3.048071773 | 0.002303149 | 0.028715559 |
| 0.153670726 | -3.047217618 | 0.002309704 | 0.028783304 |
| 0.370853979 | -3.047161689 | 0.002310134 | 0.028783304 |
| 2.434945235 | 3.04701251 | 0.002311281 | 0.028783304 |
| 0.191055163 | -3.04699515 | 0.002311414 | 0.028783304 |
| 0.143989318 | 3.046320956 | 0.002316604 | 0.028839096 |
| 0.271481592 | -3.046028956 | 0.002318855 | 0.028854058 |
| 0.576192665 | -3.045980952 | 0.002319225 | 0.028854058 |
| 0.458777381 | 3.044940804 | 0.002327261 | 0.028936411 |
| 0.32815438 | 3.044877297 | 0.002327753 | 0.028936411 |
| 0.854858858 | -3.044847948 | 0.00232798 | 0.028936411 |
| 0.922929377 | 3.043193475 | 0.002340818 | 0.029083827 |
| 0.45990982 | 3.043063397 | 0.00234183 | 0.029083827 |
| 0.065041718 | 3.043043399 | 0.002341986 | 0.029083827 |
| 2.445290288 | 3.042780239 | 0.002344034 | 0.029100383 |
| 0.144690899 | -3.042356531 | 0.002347337 | 0.029132485 |
| 0.139179879 | 3.042221214 | 0.002348392 | 0.029136692 |
| 0.147748517 | -3.041756052 | 0.002352024 | 0.02917285 |
| 0.156629187 | 3.04149598 | 0.002354057 | 0.029189159 |
| 0.139104911 | -3.041218422 | 0.002356228 | 0.029207175 |
| 0.372587134 | -3.040791659 | 0.00235957 | 0.029239687 |
| 0.299952815 | -3.040158366 | 0.002364538 | 0.029283069 |
| 0.094900429 | 3.040075293 | 0.00236519 | 0.029283069 |
| 0.167264889 | 3.040069969 | 0.002365232 | 0.029283069 |

| | | | |
|---|---|---|---|
| 0.281513921 | 3.039887945 | 0.002366662 | 0.029291853 |
| 0.36751966 | -3.039576447 | 0.002369111 | 0.029313239 |
| 0.360706381 | 3.039171347 | 0.002372299 | 0.029343756 |
| 0.430303323 | 3.038931681 | 0.002374187 | 0.029358178 |
| 0.519067661 | -3.038067501 | 0.002381006 | 0.029433551 |
| 0.205342934 | -3.037696795 | 0.002383937 | 0.029460822 |
| 0.13380512 | -3.037455408 | 0.002385847 | 0.029475469 |
| 0.72099645 | 3.037002769 | 0.002389433 | 0.029510799 |
| 0.137089949 | 3.036604917 | 0.002392588 | 0.0295408 |
| 0.241244684 | 3.036104064 | 0.002396566 | 0.029580104 |
| 3.178577914 | -3.036021002 | 0.002397227 | 0.029580104 |
| 0.209550561 | -3.035261539 | 0.002403272 | 0.029643948 |
| 0.221681721 | -3.035187877 | 0.002403859 | 0.029643948 |
| 0.685060944 | -3.034752318 | 0.002407333 | 0.029676008 |
| 0.197736167 | -3.034678964 | 0.002407918 | 0.029676008 |
| 0.205193929 | 3.034461262 | 0.002409657 | 0.029688435 |
| 0.165364547 | -3.033963434 | 0.002413637 | 0.029728086 |
| 0.409108005 | 3.033875846 | 0.002414338 | 0.029728086 |
| 0.346101554 | -3.033199826 | 0.002419753 | 0.029785747 |
| 0.401700223 | -3.032984663 | 0.002421479 | 0.029797971 |
| 0.225252255 | -3.03233023 | 0.002426736 | 0.029853621 |
| 2.462230834 | -3.03209059 | 0.002428663 | 0.029868295 |
| 0.145933252 | 3.031956796 | 0.00242974 | 0.029872501 |
| 0.167136545 | -3.031124697 | 0.002436446 | 0.029945896 |
| 0.406704626 | -3.030760642 | 0.002439385 | 0.029972963 |
| 1.550633509 | -3.030298164 | 0.002443124 | 0.030009832 |
| 0.119909099 | 3.030192427 | 0.00244398 | 0.030011274 |
| 0.181975912 | -3.029951926 | 0.002445927 | 0.030026113 |
| 0.498962366 | 3.028439841 | 0.0024582 | 0.030167673 |
| 0.884805979 | 3.028326388 | 0.002459123 | 0.030169896 |
| 0.073140575 | 3.027713847 | 0.002464113 | 0.030221993 |
| 0.131347755 | 3.027200722 | 0.0024683 | 0.030264216 |
| 0.104745226 | -3.026251304 | 0.002476064 | 0.030350261 |
| 0.174244267 | -3.026096708 | 0.002477331 | 0.030356632 |
| 2.478410989 | -3.025962159 | 0.002478433 | 0.030360993 |
| 0.079559066 | 3.02584026 | 0.002479433 | 0.030364087 |
| 0.35368914 | -3.025293924 | 0.002483916 | 0.030402267 |
| 0.124535117 | 3.025278141 | 0.002484046 | 0.030402267 |
| 0.183098189 | -3.025076835 | 0.0024857 | 0.030413355 |
| 0.117423758 | -3.024675635 | 0.002488999 | 0.030444562 |
| 0.373774933 | 3.024419267 | 0.002491109 | 0.030461212 |
| 0.278121282 | 3.024197386 | 0.002492937 | 0.030474397 |
| 0.167337304 | -3.023879289 | 0.00249556 | 0.030497287 |
| 0.091446112 | -3.023460514 | 0.002499016 | 0.030530351 |
| 0.20430856 | 3.023264751 | 0.002500634 | 0.030540932 |

| | | | |
|---|---|---|---|
| 0.10877971 | -3.021863592 | 0.002512237 | 0.030673437 |
| 0.131528113 | -3.021421536 | 0.002515908 | 0.030709037 |
| 0.09195744 | 3.021107981 | 0.002518515 | 0.030731631 |
| 0.116728193 | 3.020822222 | 0.002520893 | 0.030749533 |
| 0.141241628 | -3.020729237 | 0.002521667 | 0.030749533 |
| 0.441137366 | 3.020608805 | 0.002522671 | 0.030749533 |
| 0.266968834 | -3.020461959 | 0.002523894 | 0.030749533 |
| 0.14351393 | 3.020437017 | 0.002524102 | 0.030749533 |
| 0.361168969 | -3.020386849 | 0.00252452 | 0.030749533 |
| 0.188865086 | -3.02000718 | 0.002527687 | 0.030778884 |
| 0.595709975 | 3.019562785 | 0.002531398 | 0.030809202 |
| 0.111755504 | -3.019527599 | 0.002531692 | 0.030809202 |
| 2.486612144 | 3.019369731 | 0.002533012 | 0.030812335 |
| 2.461088597 | -3.019230634 | 0.002534175 | 0.030812335 |
| 0.096044585 | -3.019169126 | 0.00253469 | 0.030812335 |
| 0.124329623 | -3.019134325 | 0.002534981 | 0.030812335 |
| 0.368167409 | 3.018526293 | 0.002540074 | 0.030859386 |
| 0.115936354 | -3.018490937 | 0.00254037 | 0.030859386 |
| 0.094118006 | -3.018209902 | 0.002542727 | 0.030878794 |
| 0.123473501 | -3.018045563 | 0.002544107 | 0.030886319 |
| 0.273217665 | 3.017877625 | 0.002545517 | 0.030891245 |
| 0.215270082 | 3.017816303 | 0.002546032 | 0.030891245 |
| 0.402838649 | 3.016383487 | 0.002558095 | 0.03102835 |
| 0.054618978 | -3.016123983 | 0.002560285 | 0.031036246 |
| 0.096272603 | 3.016089639 | 0.002560576 | 0.031036246 |
| 0.339120379 | -3.016035106 | 0.002561036 | 0.031036246 |
| 0.154836667 | -3.015834256 | 0.002562733 | 0.031047556 |
| 0.07261771 | -3.015562308 | 0.002565032 | 0.031066156 |
| 0.353461232 | -3.01484346 | 0.002571119 | 0.031130603 |
| 0.063647462 | 3.01416078 | 0.002576912 | 0.031191453 |
| 0.544161347 | -3.01367951 | 0.002581003 | 0.031231673 |
| 0.328015232 | 3.013396328 | 0.002583413 | 0.031241263 |
| 0.117220919 | -3.013344804 | 0.002583852 | 0.031241263 |
| 0.912235943 | 3.013315549 | 0.002584101 | 0.031241263 |
| 0.259045098 | -3.012277278 | 0.002592956 | 0.031339007 |
| 0.843630235 | -3.011759581 | 0.002597382 | 0.03138317 |
| 0.119199646 | 3.011295837 | 0.002601353 | 0.031421495 |
| 0.138537272 | -3.011208649 | 0.0026021 | 0.031421495 |
| 0.108971113 | -3.010972837 | 0.002604121 | 0.031436571 |
| 0.069449942 | -3.010650269 | 0.002606889 | 0.031460642 |
| 0.189997555 | 3.01048828 | 0.00260828 | 0.031468087 |
| 0.1111093 | -3.009826064 | 0.002613973 | 0.031527419 |
| 0.124608249 | -3.009325191 | 0.002618287 | 0.031570081 |
| 0.973106913 | -3.007161281 | 0.002636998 | 0.031780605 |
| 2.449712186 | 3.007125304 | 0.00263731 | 0.031780605 |

| | | | |
| --- | --- | --- | --- |
| 0.10363738 | -3.006486825 | 0.002642855 | 0.031837985 |
| 0.490829379 | 3.006336498 | 0.002644162 | 0.031844296 |
| 0.147885121 | -3.006137168 | 0.002645896 | 0.031855743 |
| 0.268049776 | 3.006029891 | 0.00264683 | 0.03185755 |
| 2.460477233 | -3.005591901 | 0.002650645 | 0.031894027 |
| 0.209262396 | 3.005277857 | 0.002653383 | 0.031917533 |
| 0.233289597 | 3.004599486 | 0.002659308 | 0.031972369 |
| 0.227455493 | -3.004575803 | 0.002659515 | 0.031972369 |
| 0.671024973 | -3.00441468 | 0.002660924 | 0.031979852 |
| 0.073560009 | 3.004055069 | 0.002664071 | 0.032007482 |
| 0.162234956 | 3.003955915 | 0.002664939 | 0.032007482 |
| 2.474185997 | 3.003882273 | 0.002665584 | 0.032007482 |
| 2.43399128 | 3.003635311 | 0.002667749 | 0.032024014 |
| 0.148913913 | -3.002765333 | 0.002675386 | 0.032106216 |
| 0.106977836 | 3.002204574 | 0.00268032 | 0.03215593 |
| 0.311888312 | 3.001383631 | 0.002687557 | 0.032233247 |
| 0.183090003 | 2.999206062 | 0.002706842 | 0.03245496 |
| 0.072268392 | 2.99871909 | 0.002711172 | 0.032497291 |
| 0.163780998 | -2.998599574 | 0.002712235 | 0.032500458 |
| 0.227841898 | -2.997702722 | 0.002720229 | 0.032586641 |
| 0.783568213 | -2.996679776 | 0.002729373 | 0.032686547 |
| 0.096150941 | -2.995692147 | 0.002738227 | 0.032779414 |
| 0.163493726 | 2.995635108 | 0.002738739 | 0.032779414 |
| 0.122885389 | -2.995292744 | 0.002741816 | 0.032806574 |
| 0.195980119 | -2.994980658 | 0.002744622 | 0.032830497 |
| 0.380533543 | -2.994199398 | 0.002751661 | 0.032905004 |
| 0.618807132 | 2.993710847 | 0.00275607 | 0.032948044 |
| 0.065208104 | -2.993396902 | 0.002758907 | 0.032972264 |
| 0.314864845 | 2.99326095 | 0.002760136 | 0.032977263 |
| 0.212950237 | 2.993087789 | 0.002761703 | 0.032986287 |
| 0.508388921 | 2.991790296 | 0.002773467 | 0.03311707 |
| 0.080133657 | 2.991334143 | 0.002777614 | 0.033156847 |
| 0.120276182 | -2.990737193 | 0.002783049 | 0.033211977 |
| 0.304340624 | -2.990193817 | 0.002788005 | 0.033261356 |
| 2.449090493 | 2.990061772 | 0.00278921 | 0.033265977 |
| 0.774160172 | 2.989748517 | 0.002792072 | 0.033290343 |
| 0.069526067 | 2.989646469 | 0.002793005 | 0.033291703 |
| 0.20298775 | 2.988625679 | 0.002802352 | 0.033378444 |
| 0.799811625 | 2.988608211 | 0.002802512 | 0.033378444 |
| 1.474479748 | 2.988582848 | 0.002802745 | 0.033378444 |
| 1.583076636 | -2.987975785 | 0.002808318 | 0.03343502 |
| 0.102660399 | -2.986931374 | 0.00281793 | 0.033539633 |
| 0.245822002 | -2.986002596 | 0.002826502 | 0.033631822 |
| 0.109357267 | -2.985680408 | 0.002829482 | 0.033657423 |
| 2.501549728 | 2.985094159 | 0.00283491 | 0.033712135 |

| | | | |
|---|---|---|---|
| 1.618994833 | 2.984632221 | 0.002839195 | 0.033753209 |
| 0.235563824 | -2.984034955 | 0.002844743 | 0.033809281 |
| 0.141706331 | -2.983607339 | 0.002848721 | 0.033843799 |
| 1.084305195 | 2.983480424 | 0.002849903 | 0.033843799 |
| 0.134050464 | 2.983454472 | 0.002850144 | 0.033843799 |
| 0.098462533 | -2.982834162 | 0.002855927 | 0.033902563 |
| 0.08883275 | 2.982723343 | 0.002856961 | 0.03390494 |
| 0.07742244 | 2.982245396 | 0.002861425 | 0.033948011 |
| 0.167407698 | 2.981689749 | 0.002866623 | 0.033999759 |
| 0.317917472 | -2.980722453 | 0.002875693 | 0.034092631 |
| 0.175517079 | -2.980653905 | 0.002876337 | 0.034092631 |
| 0.215701903 | -2.980536383 | 0.002877441 | 0.034092631 |
| 0.076075247 | 2.980426992 | 0.002878468 | 0.034092631 |
| 0.603402826 | -2.980408063 | 0.002878646 | 0.034092631 |
| 0.22235435 | -2.980288901 | 0.002879766 | 0.034095965 |
| 0.116307132 | 2.980072283 | 0.002881804 | 0.034110153 |
| 0.198905036 | 2.978661561 | 0.002895104 | 0.034257602 |
| 0.368623494 | -2.97824233 | 0.002899067 | 0.034294517 |
| 0.638576454 | 2.978052018 | 0.002900867 | 0.034305838 |
| 0.276791708 | 2.977219387 | 0.002908758 | 0.034389147 |
| 0.105347452 | 2.976922733 | 0.002911574 | 0.03440855 |
| 2.449877823 | 2.97686821 | 0.002912092 | 0.03440855 |
| 0.145276947 | 2.976154043 | 0.002918882 | 0.034478764 |
| 0.076534719 | -2.975455788 | 0.002925535 | 0.034547316 |
| 0.125065591 | 2.974734192 | 0.002932425 | 0.034618625 |
| 0.220226316 | -2.973603223 | 0.002943254 | 0.034727451 |
| 0.202328072 | -2.973593025 | 0.002943352 | 0.034727451 |
| 0.116033996 | 2.973145858 | 0.002947643 | 0.034767997 |
| 0.129088758 | -2.972629655 | 0.002952605 | 0.034816417 |
| 0.215983282 | 2.972301646 | 0.002955761 | 0.034843532 |
| 0.448698932 | 2.971658328 | 0.002961961 | 0.034906497 |
| 2.479471592 | 2.970730574 | 0.002970923 | 0.035001966 |
| 0.149732683 | -2.970321114 | 0.002974886 | 0.035038505 |
| 0.22559459 | -2.969824113 | 0.002979703 | 0.035085075 |
| 2.438033973 | 2.969546178 | 0.0029824 | 0.035106663 |
| 0.157640406 | 2.968962878 | 0.002988067 | 0.035163191 |
| 0.265358362 | -2.968569058 | 0.002991899 | 0.035198095 |
| 0.064293043 | 2.968352381 | 0.002994009 | 0.03521273 |
| 2.453828903 | 2.967038239 | 0.003006836 | 0.035353361 |
| 0.367104778 | -2.966651348 | 0.003010621 | 0.03538764 |
| 0.161513179 | -2.965269011 | 0.003024184 | 0.035536779 |
| 0.213828672 | 2.963213993 | 0.003044448 | 0.035764571 |
| 0.11812789 | -2.962712333 | 0.003049414 | 0.035812558 |
| 0.201577366 | 2.962458964 | 0.003051925 | 0.035831696 |
| 0.24289064 | 2.962208521 | 0.003054409 | 0.035850503 |

| | | | |
|---|---|---|---|
| 0.141019903 | -2.961671921 | 0.003059736 | 0.035902671 |
| 2.443939699 | 2.961513549 | 0.00306131 | 0.035910777 |
| 0.452575072 | 2.96122864 | 0.003064144 | 0.035925614 |
| 0.206624282 | -2.961156718 | 0.003064859 | 0.035925614 |
| 0.392477179 | -2.961119892 | 0.003065226 | 0.035925614 |
| 0.294861792 | 2.96060308 | 0.003070374 | 0.035975576 |
| 0.157022551 | 2.960287281 | 0.003073523 | 0.036002102 |
| 0.252314595 | -2.960057089 | 0.00307582 | 0.036018636 |
| 0.381100301 | -2.959892204 | 0.003077467 | 0.036027542 |
| 0.522820313 | -2.959426806 | 0.003082119 | 0.036071617 |
| 0.096995391 | 2.958900493 | 0.003087388 | 0.036122881 |
| 0.123591089 | 2.958772539 | 0.00308867 | 0.036125033 |
| 0.068741896 | -2.958704815 | 0.003089349 | 0.036125033 |
| 0.347829149 | 2.958562162 | 0.003090779 | 0.036131366 |
| 0.159643893 | 2.958154699 | 0.003094868 | 0.036168763 |
| 0.052549527 | -2.957994738 | 0.003096474 | 0.036177139 |
| 0.146799147 | 2.957688257 | 0.003099554 | 0.036202721 |
| 0.581421468 | -2.957479362 | 0.003101655 | 0.036214246 |
| 0.23563644 | -2.957413058 | 0.003102322 | 0.036214246 |
| 0.131478357 | 2.957271412 | 0.003103748 | 0.036220488 |
| 0.120455015 | 2.956291231 | 0.003113629 | 0.036315373 |
| 0.24382251 | -2.956287704 | 0.003113665 | 0.036315373 |
| 0.117499663 | 2.956020907 | 0.00311636 | 0.036336378 |
| 2.494508996 | 2.954905661 | 0.003127647 | 0.036457529 |
| 0.156443997 | -2.954570017 | 0.003131051 | 0.03648675 |
| 0.508049092 | -2.954110996 | 0.003135712 | 0.036530596 |
| 0.114847171 | 2.953547903 | 0.003141438 | 0.036586825 |
| 2.469855288 | 2.951996595 | 0.003157264 | 0.036760608 |
| 0.206965045 | -2.949992133 | 0.00317782 | 0.036989354 |
| 0.117871564 | 2.949848817 | 0.003179295 | 0.036995797 |
| 0.171350834 | 2.94976146 | 0.003180194 | 0.036995797 |
| 0.162701441 | -2.949601083 | 0.003181845 | 0.037004417 |
| 0.236334041 | -2.949360267 | 0.003184325 | 0.037022676 |
| 0.883257723 | 2.949077162 | 0.003187244 | 0.037046015 |
| 0.100280791 | -2.948403404 | 0.003194199 | 0.037116251 |
| 0.302045985 | 2.948133362 | 0.003196991 | 0.037138076 |
| 0.211682415 | -2.948026962 | 0.003198092 | 0.037140249 |
| 0.364876673 | 2.947164063 | 0.00320703 | 0.037227741 |
| 0.181712758 | -2.947122917 | 0.003207457 | 0.037227741 |
| 0.287502874 | 2.946943957 | 0.003209314 | 0.037238662 |
| 0.088487453 | 2.946634738 | 0.003212524 | 0.037265282 |
| 0.119643249 | 2.946282819 | 0.003216182 | 0.037297068 |
| 0.345082564 | -2.944728767 | 0.003232379 | 0.037474212 |
| 0.137364764 | -2.944216888 | 0.00323773 | 0.037525551 |
| 0.350042782 | 2.943834318 | 0.003241735 | 0.037557753 |

| | | | |
|---|---|---|---|
| 0.093858638 | -2.943693125 | 0.003243214 | 0.037557753 |
| 0.416259662 | 2.943638214 | 0.003243789 | 0.037557753 |
| 0.115500788 | 2.943598705 | 0.003244204 | 0.037557753 |
| 2.490728658 | 2.942998405 | 0.003250501 | 0.037619945 |
| 0.235980987 | -2.942711709 | 0.003253512 | 0.037644083 |
| 0.08593897 | 2.94257715 | 0.003254927 | 0.037649733 |
| 0.129121353 | -2.942475349 | 0.003255997 | 0.037651402 |
| 0.539219078 | 2.942380228 | 0.003256997 | 0.037652262 |
| 0.199962246 | -2.942088067 | 0.003260072 | 0.037677091 |
| 0.186583023 | -2.941724055 | 0.003263906 | 0.037710686 |
| 0.507721474 | 2.941600294 | 0.003265211 | 0.037715041 |
| 0.278142155 | -2.941445736 | 0.003266841 | 0.03772315 |
| 0.284825794 | 2.938338303 | 0.003299767 | 0.038092544 |
| 0.148292532 | -2.937888045 | 0.003304563 | 0.038137081 |
| 0.180660229 | -2.937289027 | 0.003310954 | 0.038199987 |
| 0.232077871 | 2.936694568 | 0.003317306 | 0.038245494 |
| 0.490958384 | -2.93669455 | 0.003317307 | 0.038245494 |
| 0.102222985 | 2.936655918 | 0.00331772 | 0.038245494 |
| 0.398820367 | -2.936039831 | 0.003324316 | 0.038292419 |
| 0.07269897 | 2.936013398 | 0.0033246 | 0.038292419 |
| 0.085754273 | -2.93601187 | 0.003324616 | 0.038292419 |
| 0.098949226 | 2.935743806 | 0.00332749 | 0.038306993 |
| 0.512053716 | 2.935718112 | 0.003327766 | 0.038306993 |
| 0.103697371 | 2.935474161 | 0.003330383 | 0.038326275 |
| 0.120686746 | -2.934740252 | 0.00333827 | 0.038406164 |
| 0.087577836 | 2.934448338 | 0.003341412 | 0.038431434 |
| 0.253982289 | 2.932597065 | 0.003361398 | 0.038650377 |
| 3.222883962 | -2.932476706 | 0.003362701 | 0.038654429 |
| 0.656233905 | 2.931987806 | 0.003368 | 0.038700639 |
| 0.616793596 | 2.931930141 | 0.003368625 | 0.038700639 |
| 0.309417653 | 2.930097394 | 0.003388558 | 0.038918639 |
| 0.273357148 | -2.928880451 | 0.003401852 | 0.039060297 |
| 0.101645995 | 2.928221774 | 0.003409068 | 0.039132095 |
| 2.488756311 | 2.928002978 | 0.003411468 | 0.039148591 |
| 0.15993192 | -2.927704914 | 0.00341474 | 0.039164901 |
| 0.201574334 | -2.927697989 | 0.003414816 | 0.039164901 |
| 0.089173823 | 2.927195862 | 0.003420334 | 0.03921713 |
| 1.285468458 | 2.926990552 | 0.003422593 | 0.039231964 |
| 0.181223746 | 2.926735021 | 0.003425406 | 0.039253143 |
| 0.466671951 | 2.926336096 | 0.003429802 | 0.039292443 |
| 0.111144302 | -2.925013816 | 0.003444409 | 0.039448674 |
| 0.077401145 | 2.924898105 | 0.00344569 | 0.039452232 |
| 0.295451418 | 2.924650498 | 0.003448433 | 0.039472518 |
| 0.380566451 | -2.92451586 | 0.003449925 | 0.039478483 |
| 0.196627645 | -2.924415496 | 0.003451038 | 0.039480104 |

| | | | |
|---|---|---|---|
| 0.078416335 | -2.924073325 | 0.003454834 | 0.039512411 |
| 0.157977882 | -2.923700329 | 0.003458976 | 0.03954866 |
| 0.08996706 | 2.923531536 | 0.003460852 | 0.039558984 |
| 0.264127892 | -2.923095538 | 0.003465702 | 0.039595472 |
| 0.12787185 | 2.923069485 | 0.003465992 | 0.039595472 |
| 0.141745442 | -2.921654074 | 0.00348178 | 0.039764668 |
| 0.134905718 | 2.920641072 | 0.00349312 | 0.039882944 |
| 0.738514313 | 2.920553832 | 0.003494098 | 0.039882944 |
| 2.495057474 | -2.920145381 | 0.003498681 | 0.039924048 |
| 0.860520017 | 2.919443576 | 0.003506569 | 0.040002825 |
| 0.611652526 | 2.919127407 | 0.003510127 | 0.040032189 |
| 2.506317671 | 2.918952292 | 0.0035121 | 0.040043452 |
| 3.219408302 | -2.91874777 | 0.003514405 | 0.040058498 |
| 0.163672733 | 2.91815512 | 0.003521091 | 0.040123468 |
| 0.084925312 | -2.917792684 | 0.003525186 | 0.040158876 |
| 0.155111262 | -2.917515886 | 0.003528317 | 0.040183278 |
| 0.079135069 | -2.917418067 | 0.003529424 | 0.040184628 |
| 0.104639722 | -2.917165564 | 0.003532282 | 0.040205916 |
| 0.289343003 | -2.916811282 | 0.003536297 | 0.040240344 |
| 0.125915521 | -2.916553349 | 0.003539222 | 0.040262363 |
| 0.30120666 | 2.916078511 | 0.003544613 | 0.040312412 |
| 0.201621057 | 2.915691404 | 0.003549013 | 0.040349373 |
| 0.213907984 | 2.915618062 | 0.003549848 | 0.040349373 |
| 0.44492448 | -2.914752481 | 0.003559707 | 0.040450135 |
| 0.063728469 | 2.914635151 | 0.003561046 | 0.040454038 |
| 0.174897764 | -2.914433144 | 0.003563351 | 0.04046892 |
| 0.292405254 | 2.914145621 | 0.003566635 | 0.040494902 |
| 0.297399685 | 2.913690672 | 0.003571836 | 0.040542636 |
| 0.173114428 | -2.913483832 | 0.003574203 | 0.040558181 |
| 0.080789671 | -2.912249143 | 0.003588363 | 0.040707495 |
| 0.143393466 | 2.911817506 | 0.003593325 | 0.040752416 |
| 0.11715801 | 2.911318348 | 0.003599071 | 0.0408062 |
| 0.192906504 | 2.911161608 | 0.003600877 | 0.040815295 |
| 0.201363159 | -2.910189095 | 0.003612101 | 0.040931109 |
| 0.13282915 | -2.909454377 | 0.003620602 | 0.041016006 |
| 0.1729529 | 2.908433424 | 0.003632445 | 0.041138706 |
| 0.071590538 | -2.907698583 | 0.003640991 | 0.041224007 |
| 2.501128073 | -2.907481123 | 0.003643523 | 0.041240971 |
| 0.072528644 | 2.907395755 | 0.003644518 | 0.041240971 |
| 0.070709116 | 2.907256211 | 0.003646144 | 0.041247895 |
| 0.17973649 | -2.906313798 | 0.003657145 | 0.041354214 |
| 0.231681749 | 2.906276857 | 0.003657577 | 0.041354214 |
| 0.236467254 | 2.905728678 | 0.00366399 | 0.041405123 |
| 0.239826605 | 2.905636342 | 0.003665071 | 0.041405123 |
| 0.187003853 | -2.905630949 | 0.003665135 | 0.041405123 |

| | | | |
|---|---|---|---|
| 0.211437769 | -2.905401774 | 0.00366782 | 0.041423946 |
| 0.114663813 | -2.905125119 | 0.003671063 | 0.041449066 |
| 0.184520215 | 2.904591185 | 0.003677331 | 0.041508304 |
| 0.498159897 | 2.90219943 | 0.003705526 | 0.041814949 |
| 0.130823722 | 2.902030598 | 0.003707523 | 0.041816741 |
| 0.577516192 | -2.902012161 | 0.003707741 | 0.041816741 |
| 0.087593058 | -2.901806498 | 0.003710176 | 0.041832599 |
| 0.115428053 | -2.901519146 | 0.003713581 | 0.041859376 |
| 0.168295655 | -2.900316488 | 0.003727861 | 0.04200869 |
| 0.087261712 | 2.900181182 | 0.00372947 | 0.042015184 |
| 1.053421194 | -2.899945697 | 0.003732273 | 0.042035114 |
| 0.11216605 | 2.899829737 | 0.003733654 | 0.042039022 |
| 0.267471948 | -2.898996109 | 0.003743595 | 0.042132841 |
| 0.233653217 | -2.898873852 | 0.003745055 | 0.042132841 |
| 0.150242055 | -2.898870504 | 0.003745095 | 0.042132841 |
| 0.13763049 | 2.89794282 | 0.003756191 | 0.042245975 |
| 0.306546862 | -2.896913463 | 0.003768537 | 0.042373112 |
| 0.559461158 | 2.89599006 | 0.003779644 | 0.042486247 |
| 0.085885477 | 2.895195139 | 0.003789229 | 0.04258222 |
| 0.082673189 | 2.895048165 | 0.003791004 | 0.042590391 |
| 0.178992293 | -2.894182855 | 0.003801467 | 0.042696147 |
| 0.32514795 | -2.892686425 | 0.003819624 | 0.042888231 |
| 0.429727459 | 2.892508788 | 0.003821785 | 0.042900644 |
| 0.390440152 | 2.892361732 | 0.003823574 | 0.042908884 |
| 0.528869204 | 2.892062886 | 0.003827213 | 0.04293787 |
| 0.213435673 | -2.891620623 | 0.003832604 | 0.042986491 |
| 0.281572465 | -2.891471677 | 0.003834422 | 0.042995011 |
| 0.263712654 | 2.890191793 | 0.003850069 | 0.043151936 |
| 0.160084681 | 2.890153368 | 0.003850539 | 0.043151936 |
| 0.228074048 | -2.889741018 | 0.003855593 | 0.043196668 |
| 1.108088231 | -2.889297621 | 0.003861034 | 0.043245714 |
| 0.755285035 | -2.889148148 | 0.00386287 | 0.043254361 |
| 0.17887388 | 2.888883896 | 0.003866118 | 0.043278806 |
| 0.175478402 | 2.888554005 | 0.003870176 | 0.043312304 |
| 0.141861778 | 2.888073542 | 0.003876092 | 0.043366583 |
| 0.521348125 | 2.887879725 | 0.003878481 | 0.043381375 |
| 0.105159782 | 2.887648702 | 0.003881331 | 0.043401307 |
| 0.108037235 | 2.887117449 | 0.003887891 | 0.043462706 |
| 0.119875748 | 2.886858461 | 0.003891092 | 0.043486539 |
| 0.088140697 | 2.886666179 | 0.003893471 | 0.043501164 |
| 0.087367944 | 2.886339504 | 0.003897515 | 0.043534383 |
| 0.226902626 | 2.886250739 | 0.003898614 | 0.043534704 |
| 0.131777709 | 2.886108122 | 0.003900381 | 0.043542478 |
| 0.180738274 | -2.885525581 | 0.003907607 | 0.043603842 |
| 0.610500503 | -2.885492072 | 0.003908023 | 0.043603842 |

| | | | |
| --- | --- | --- | --- |
| 0.277766206 | -2.885134341 | 0.003912467 | 0.043627681 |
| 0.487168331 | 2.885063084 | 0.003913352 | 0.043627681 |
| 0.352180793 | -2.88506096 | 0.003913379 | 0.043627681 |
| 2.510131524 | 2.884788322 | 0.003916769 | 0.043653509 |
| 0.592992089 | 2.884125468 | 0.003925023 | 0.043733516 |
| 2.478180935 | 2.88383034 | 0.003928704 | 0.043762528 |
| 0.319131237 | -2.882350539 | 0.003947203 | 0.043956559 |
| 3.219333414 | -2.882019921 | 0.003951348 | 0.043990659 |
| 0.559937959 | 2.881675097 | 0.003955674 | 0.044026769 |
| 1.239595522 | 2.881211307 | 0.0039615 | 0.044079543 |
| 0.088195958 | 2.881005056 | 0.003964093 | 0.04409633 |
| 0.08686715 | 2.880572182 | 0.00396954 | 0.044144851 |
| 0.134283263 | -2.879579131 | 0.003982064 | 0.04427201 |
| 0.202517348 | 2.879490052 | 0.003983189 | 0.044272412 |
| 0.198443542 | -2.879160676 | 0.003987351 | 0.044306567 |
| 0.173290567 | 2.878094614 | 0.004000851 | 0.044437563 |
| 0.104130906 | -2.878057173 | 0.004001326 | 0.044437563 |
| 1.452122742 | 2.877896761 | 0.004003361 | 0.044448024 |
| 0.508593083 | 2.877688759 | 0.004006002 | 0.044465197 |
| 0.65283981 | -2.877547347 | 0.004007798 | 0.04447299 |
| 0.282131445 | 2.877293848 | 0.004011019 | 0.044496592 |
| 0.466649482 | 2.876860357 | 0.004016533 | 0.044545608 |
| 0.455916752 | -2.876747491 | 0.00401797 | 0.044546917 |
| 0.273270827 | -2.876678965 | 0.004018842 | 0.044546917 |
| 0.126514204 | -2.876235918 | 0.004024488 | 0.044597337 |
| 0.290463323 | -2.876136368 | 0.004025757 | 0.04459925 |
| 0.461882068 | -2.875337087 | 0.004035964 | 0.044697694 |
| 0.18235327 | -2.875268361 | 0.004036842 | 0.044697694 |
| 0.133142103 | -2.875179672 | 0.004037976 | 0.04469808 |
| 2.51806114 | -2.873259921 | 0.004062597 | 0.044958377 |
| 1.280637059 | -2.8728177 | 0.004068288 | 0.045007213 |
| 0.240399212 | 2.872719524 | 0.004069552 | 0.045007213 |
| 0.18905903 | 2.872332513 | 0.00407454 | 0.045007213 |
| 1.407341485 | 2.872315526 | 0.004074759 | 0.045007213 |
| 1.407341485 | 2.872315526 | 0.004074759 | 0.045007213 |
| 1.407341485 | 2.872315526 | 0.004074759 | 0.045007213 |
| 1.407341485 | 2.872315526 | 0.004074759 | 0.045007213 |
| 0.121102605 | 2.872065252 | 0.004077988 | 0.04502551 |
| 0.36883514 | 2.872015441 | 0.00407863 | 0.04502551 |
| 0.085565307 | -2.87165196 | 0.004083324 | 0.04506509 |
| 0.392559722 | -2.871356341 | 0.004087145 | 0.045095019 |
| 0.063742755 | 2.871228297 | 0.004088801 | 0.045101051 |
| 0.532702204 | -2.871031473 | 0.004091348 | 0.045116903 |
| 0.146083099 | -2.870530261 | 0.00409784 | 0.045176238 |
| 0.43378951 | -2.868923728 | 0.004118711 | 0.045391083 |

| | | | |
|---|---|---|---|
| 0.491425801 | -2.868858493 | 0.004119561 | 0.045391083 |
| 1.075883812 | -2.868131061 | 0.004129045 | 0.04548268 |
| 0.561759355 | -2.868049354 | 0.004130111 | 0.04548268 |
| 0.091515595 | -2.867332561 | 0.004139478 | 0.045560951 |
| 0.165155397 | 2.867311021 | 0.00413976 | 0.045560951 |
| 0.091263766 | 2.867248292 | 0.00414058 | 0.045560951 |
| 1.202180018 | -2.867089761 | 0.004142655 | 0.045571447 |
| 2.503136625 | 2.866927756 | 0.004144776 | 0.045582448 |
| 0.098501824 | 2.865292684 | 0.00416624 | 0.045801499 |
| 0.111542135 | -2.865168892 | 0.004167869 | 0.045801499 |
| 0.270244495 | -2.865127483 | 0.004168414 | 0.045801499 |
| 0.207195106 | 2.865067751 | 0.0041692 | 0.045801499 |
| 0.201093225 | 2.864938641 | 0.004170901 | 0.045807799 |
| 0.276370935 | -2.86442288 | 0.004177699 | 0.045870071 |
| 2.523820889 | 2.864320411 | 0.004179051 | 0.045872526 |
| 0.249600745 | -2.864016635 | 0.00418306 | 0.045904149 |
| 2.55330548 | -2.86383376 | 0.004185476 | 0.045906752 |
| 0.203405298 | -2.863827728 | 0.004185556 | 0.045906752 |
| 2.526110262 | -2.863177385 | 0.004194157 | 0.045988681 |
| 0.212314832 | -2.861892937 | 0.004211191 | 0.046140795 |
| 1.584693993 | 2.861874664 | 0.004211434 | 0.046140795 |
| 1.584693993 | 2.861874664 | 0.004211434 | 0.046140795 |
| 3.225562889 | -2.86172562 | 0.004213415 | 0.04615006 |
| 0.095088818 | 2.861476833 | 0.004216723 | 0.046173857 |
| 0.076888502 | -2.861324567 | 0.004218749 | 0.046183603 |
| 0.112808109 | 2.859888714 | 0.004237897 | 0.046380731 |
| 0.380570696 | -2.859456958 | 0.00424367 | 0.046423103 |
| 0.331953579 | 2.859428398 | 0.004244052 | 0.046423103 |
| 0.173276308 | -2.858719644 | 0.004253545 | 0.046514428 |
| 2.53851137 | -2.858514138 | 0.004256301 | 0.046532052 |
| 0.157397891 | 2.85830259 | 0.00425914 | 0.046550572 |
| 0.115784537 | 2.858136213 | 0.004261374 | 0.046562471 |
| 0.510656619 | -2.857701426 | 0.004267217 | 0.046603108 |
| 0.217118978 | -2.857584132 | 0.004268795 | 0.046603108 |
| 0.075585124 | -2.857583407 | 0.004268804 | 0.046603108 |
| 0.352510435 | -2.857518444 | 0.004269678 | 0.046603108 |
| 0.134717901 | 2.857318427 | 0.00427237 | 0.046619972 |
| 0.599248878 | -2.85684453 | 0.004278754 | 0.046677103 |
| 0.253611199 | 2.85655307 | 0.004282684 | 0.046707448 |
| 1.460062712 | 2.856269211 | 0.004286515 | 0.046729849 |
| 0.283291438 | 2.856230586 | 0.004287037 | 0.046729849 |
| 0.134773042 | 2.855354262 | 0.004298885 | 0.046835263 |
| 0.689418999 | 2.855311492 | 0.004299464 | 0.046835263 |
| 0.238523155 | -2.855259833 | 0.004300163 | 0.046835263 |
| 0.327874156 | -2.854924107 | 0.004304711 | 0.046860604 |

| | | | |
|---|---|---|---|
| 3.254163774 | 2.854832916 | 0.004305948 | 0.046860604 |
| 3.254163774 | 2.854832916 | 0.004305948 | 0.046860604 |
| 0.407605011 | -2.85400258 | 0.004317218 | 0.046970686 |
| 0.191395827 | 2.853715282 | 0.004321124 | 0.047000604 |
| 0.286767674 | -2.853335541 | 0.004326291 | 0.047044225 |
| 0.415979908 | 2.852946015 | 0.004331598 | 0.047072342 |
| 0.107914026 | -2.852901662 | 0.004332203 | 0.047072342 |
| 0.35972567 | 2.852890815 | 0.00433235 | 0.047072342 |
| 0.305051257 | -2.852279949 | 0.004340685 | 0.047150304 |
| 0.398661444 | 2.851691514 | 0.004348728 | 0.04722505 |
| 0.104209462 | -2.85147989 | 0.004351624 | 0.047243878 |
| 0.429475438 | -2.850937432 | 0.004359055 | 0.047311917 |
| 0.336395005 | 2.850677946 | 0.004362613 | 0.047337904 |
| 0.136907468 | 2.850417636 | 0.004366186 | 0.047364028 |
| 0.727429358 | 2.84998918 | 0.004372072 | 0.047401363 |
| 0.259396336 | -2.849918873 | 0.004373038 | 0.047401363 |
| 0.0819295 | 2.849912564 | 0.004373125 | 0.047401363 |
| 0.252587895 | -2.849647186 | 0.004376775 | 0.047425408 |
| 0.482845641 | -2.849581698 | 0.004377676 | 0.047425408 |
| 0.160395967 | 2.849104002 | 0.004384255 | 0.047484023 |
| 0.113667017 | 2.848165573 | 0.004397204 | 0.047611591 |
| 0.111445152 | -2.847782018 | 0.004402507 | 0.047647996 |
| 0.332983866 | -2.847752861 | 0.00440291 | 0.047647996 |
| 0.088609156 | 2.847589205 | 0.004405175 | 0.047659817 |
| 0.489569344 | 2.847259306 | 0.004409743 | 0.047696546 |
| 0.242941261 | 2.846821797 | 0.004415807 | 0.047749441 |
| 0.201615046 | -2.846388578 | 0.00442182 | 0.047801744 |
| 0.245493538 | 2.846268498 | 0.004423488 | 0.047807064 |
| 3.274023086 | 2.844797929 | 0.004443961 | 0.048015558 |
| 0.114547601 | 2.844560365 | 0.004447276 | 0.048038613 |
| 0.155616063 | 2.844212583 | 0.004452133 | 0.048078309 |
| 0.268244551 | -2.843852329 | 0.00445717 | 0.04811992 |
| 0.116369675 | 2.843202109 | 0.004466274 | 0.048205405 |
| 0.547638513 | 2.843018741 | 0.004468844 | 0.048220348 |
| 0.128827059 | 2.842250287 | 0.004479631 | 0.048323914 |
| 0.074272303 | -2.841491198 | 0.004490309 | 0.048426257 |
| 0.102310804 | 2.840165352 | 0.004509015 | 0.048615103 |
| 0.081311224 | 2.839904765 | 0.0045127 | 0.048641933 |
| 0.190691246 | -2.839580189 | 0.004517294 | 0.048678542 |
| 0.347377214 | -2.838918645 | 0.00452667 | 0.048766649 |
| 0.456967518 | -2.838223411 | 0.004536542 | 0.048860057 |
| 0.157301757 | -2.83644605 | 0.004561868 | 0.049107362 |
| 3.258130277 | 2.83644251 | 0.004561919 | 0.049107362 |
| 0.302321477 | -2.836164573 | 0.004565891 | 0.04913711 |
| 0.138459759 | -2.836004651 | 0.004568178 | 0.049148712 |

| | | | |
|---|---|---|---|
| 0.099928262 | 2.83571372 | 0.004572341 | 0.049180488 |
| 0.375043141 | 2.835220432 | 0.004579408 | 0.049236513 |
| 0.53758952 | 2.835181082 | 0.004579972 | 0.049236513 |
| 0.474349259 | -2.834986098 | 0.004582768 | 0.04925355 |
| 0.19499082 | 2.834811679 | 0.004585271 | 0.049267424 |
| 0.214571078 | 2.834365864 | 0.004591673 | 0.049323181 |
| 3.271330797 | 2.834194157 | 0.004594141 | 0.049336658 |
| 2.587973318 | 2.833566277 | 0.004603176 | 0.049420633 |
| 0.357246966 | 2.833266919 | 0.00460749 | 0.049449692 |
| 1.001566657 | -2.833209639 | 0.004608315 | 0.049449692 |
| 0.104147395 | -2.833067984 | 0.004610358 | 0.049458558 |
| 0.125754948 | -2.831661389 | 0.004630686 | 0.049663525 |
| 0.172371483 | 2.831470495 | 0.004633451 | 0.049680075 |
| 0.220220066 | 2.830719132 | 0.004644348 | 0.049783791 |
| 0.501974666 | -2.830257229 | 0.004651059 | 0.049842586 |
| 0.107292561 | 2.829639151 | 0.004660053 | 0.049925807 |
| 1.451898961 | 2.82764669 | 0.004689153 | 0.050206189 |
| 0.196982564 | 2.827596742 | 0.004689884 | 0.050206189 |
| 2.530670867 | 2.827593736 | 0.004689928 | 0.050206189 |
| 0.081312962 | 2.827248214 | 0.004694992 | 0.050247167 |
| 0.140278487 | -2.826528351 | 0.004705558 | 0.050346992 |
| 0.243293488 | 2.82628958 | 0.004709067 | 0.050371285 |
| 1.336863185 | -2.825781707 | 0.004716539 | 0.050437943 |
| 0.239900072 | -2.825191441 | 0.004725237 | 0.050517672 |
| 0.07202047 | 2.824843301 | 0.004730374 | 0.05054313 |
| 0.416754988 | 2.824785332 | 0.00473123 | 0.05054313 |
| 0.087397774 | -2.824777343 | 0.004731348 | 0.05054313 |
| 0.274044397 | -2.822896031 | 0.0047592 | 0.050824156 |
| 2.557567696 | -2.822831712 | 0.004760155 | 0.050824156 |
| 0.510954989 | 2.822618165 | 0.004763326 | 0.050844665 |
| 0.118928723 | 2.822252468 | 0.004768762 | 0.050886102 |
| 2.522191423 | 2.822188613 | 0.004769712 | 0.050886102 |
| 0.229488832 | -2.822013072 | 0.004772323 | 0.050891175 |
| 0.084746896 | 2.821988392 | 0.00477269 | 0.050891175 |
| 0.192470938 | 2.821665893 | 0.004777492 | 0.050929018 |
| 0.862499726 | -2.821459259 | 0.004780571 | 0.050948481 |
| 0.153608006 | 2.820963742 | 0.004787961 | 0.05100409 |
| 0.231564584 | -2.820930207 | 0.004788462 | 0.05100409 |
| 0.077566003 | 2.820857172 | 0.004789552 | 0.05100409 |
| 0.089669829 | 2.819760482 | 0.004805951 | 0.051165317 |
| 0.102570929 | 2.819463539 | 0.0048104 | 0.051190058 |
| 2.552952322 | 2.81943731 | 0.004810793 | 0.051190058 |
| 2.523709628 | 2.818584303 | 0.004823594 | 0.051310764 |
| 0.123784424 | 2.818513343 | 0.004824661 | 0.051310764 |
| 0.074555933 | -2.817955412 | 0.004833052 | 0.051371064 |

| | | | |
|---|---|---|---|
| 0.877239133 | -2.817955326 | 0.004833053 | 0.051371064 |
| 3.26137698 | -2.817884407 | 0.004834121 | 0.051371064 |
| 2.567333772 | 2.817694178 | 0.004836986 | 0.051388075 |
| 0.071458077 | 2.81757161 | 0.004838832 | 0.051394264 |
| 0.118082038 | -2.817213575 | 0.00484423 | 0.051438158 |
| 0.389766483 | -2.816645494 | 0.004852806 | 0.051515764 |
| 0.104180804 | -2.816370653 | 0.00485696 | 0.051537645 |
| 0.488728774 | -2.816191258 | 0.004859673 | 0.051537645 |
| 0.237330098 | -2.816179362 | 0.004859853 | 0.051537645 |
| 0.140102531 | -2.816173765 | 0.004859937 | 0.051537645 |
| 1.001829709 | 2.815949058 | 0.004863338 | 0.051560257 |
| 0.233506012 | 2.815668234 | 0.00486759 | 0.05159189 |
| 0.302550793 | 2.81543315 | 0.004871153 | 0.051616195 |
| 0.23998628 | 2.815039172 | 0.004877129 | 0.051654122 |
| 0.764279329 | -2.815029663 | 0.004877273 | 0.051654122 |
| 3.277604225 | -2.814896244 | 0.004879298 | 0.051662114 |
| 0.887338149 | -2.814424846 | 0.00488646 | 0.051724472 |
| 3.273606014 | 2.814179073 | 0.004890198 | 0.051750564 |
| 0.130487456 | 2.813202349 | 0.004905077 | 0.051894519 |
| 0.234176714 | 2.81276003 | 0.004911829 | 0.051952433 |
| 0.199108087 | -2.812572009 | 0.004914702 | 0.051969297 |
| 0.37237112 | 2.811179815 | 0.004936019 | 0.052181106 |
| 0.243986446 | -2.811096388 | 0.004937299 | 0.052181106 |
| 0.152476773 | -2.810881187 | 0.004940603 | 0.052202449 |
| 1.498149445 | 2.809379005 | 0.004963717 | 0.052433053 |
| 0.152161106 | -2.808708106 | 0.004974072 | 0.052528787 |
| 0.209418467 | 2.808162525 | 0.004982507 | 0.052604203 |
| 0.491419989 | -2.808001724 | 0.004984996 | 0.052616814 |
| 0.345896017 | 2.807492584 | 0.004992883 | 0.052686383 |
| 0.199906848 | -2.807392648 | 0.004994432 | 0.052689058 |
| 0.10878932 | 2.807270347 | 0.004996329 | 0.052695395 |
| 0.157882588 | -2.806839839 | 0.005003011 | 0.052752183 |
| 0.287760222 | 2.806268914 | 0.005011885 | 0.052832047 |
| 0.348880812 | 2.805825112 | 0.005018792 | 0.052891151 |
| 1.627945089 | -2.805606536 | 0.005022198 | 0.052913322 |
| 0.973233817 | 2.804487808 | 0.005039659 | 0.053080299 |
| 0.209867466 | 2.804423995 | 0.005040657 | 0.053080299 |
| 2.536102711 | 2.804220238 | 0.005043844 | 0.053100105 |
| 0.314491885 | -2.80391175 | 0.005048672 | 0.053137177 |
| 0.415331633 | -2.802828369 | 0.005065662 | 0.053295845 |
| 0.115131302 | 2.802783338 | 0.005066369 | 0.053295845 |
| 0.269994 | 2.801813704 | 0.005081621 | 0.053442458 |
| 0.138207324 | -2.801382913 | 0.00508841 | 0.053489637 |
| 0.142534939 | -2.801362121 | 0.005088738 | 0.053489637 |
| 0.200494277 | 2.800932882 | 0.005095512 | 0.053546991 |

| | | | |
|---|---|---|---|
| 0.381493132 | 2.800693381 | 0.005099294 | 0.053572898 |
| 0.328787485 | -2.799525335 | 0.00511778 | 0.053753216 |
| 0.878024376 | 2.798671897 | 0.005131325 | 0.053881562 |
| 3.270984573 | -2.798410677 | 0.005135477 | 0.053911239 |
| 0.426533402 | -2.79814796 | 0.005139656 | 0.053941183 |
| 0.348843078 | 2.797846051 | 0.005144463 | 0.053977693 |
| 0.278238925 | 2.797430674 | 0.005151082 | 0.054033202 |
| 0.105501412 | 2.797260664 | 0.005153794 | 0.054039122 |
| 0.383897028 | 2.797228627 | 0.005154305 | 0.054039122 |
| 0.145075047 | -2.797004147 | 0.005157887 | 0.054062742 |
| 2.531166074 | 2.796704711 | 0.005162669 | 0.05409892 |
| 0.193120896 | -2.794467937 | 0.00519852 | 0.054460554 |
| 0.175947862 | 2.794255016 | 0.005201944 | 0.054482389 |
| 0.948544727 | 2.79371001 | 0.005210718 | 0.054560232 |
| 0.270701141 | 2.792683333 | 0.005227284 | 0.054719593 |
| 0.618198377 | 2.792235591 | 0.005234523 | 0.054772787 |
| 0.195578206 | -2.79220242 | 0.00523506 | 0.054772787 |
| 0.544208879 | -2.791292173 | 0.005249806 | 0.054912943 |
| 3.288141465 | 2.791160385 | 0.005251944 | 0.054921179 |
| 0.090290656 | 2.789997981 | 0.005270837 | 0.055100504 |
| 0.211223396 | -2.789887792 | 0.005272631 | 0.055100504 |
| 0.113491966 | -2.789804589 | 0.005273986 | 0.055100504 |
| 0.072543898 | 2.789772231 | 0.005274513 | 0.055100504 |
| 0.13179113 | 2.788534752 | 0.005294707 | 0.055285776 |
| 0.411279166 | -2.788518761 | 0.005294968 | 0.055285776 |
| 0.18731345 | 2.78832252 | 0.005298177 | 0.055305077 |
| 0.154923951 | 2.786445496 | 0.005328958 | 0.055612107 |
| 0.383150625 | -2.786210011 | 0.005332831 | 0.055638245 |
| 0.109562381 | 2.785775366 | 0.005339986 | 0.055698605 |
| 0.404742826 | -2.785200973 | 0.005349456 | 0.055783063 |
| 0.131314152 | 2.784466713 | 0.005361582 | 0.055891303 |
| 0.074817885 | 2.784387653 | 0.00536289 | 0.055891303 |
| 0.248331205 | -2.784322962 | 0.005363959 | 0.055891303 |
| 0.346533815 | -2.78401867 | 0.005368994 | 0.055891582 |
| 0.222186052 | -2.783986244 | 0.005369531 | 0.055891582 |
| 0.900648122 | -2.78396372 | 0.005369904 | 0.055891582 |
| 1.272468428 | 2.783942527 | 0.005370255 | 0.055891582 |
| 0.318764622 | -2.783906005 | 0.00537086 | 0.055891582 |
| 0.059745943 | -2.783690865 | 0.005374423 | 0.055898228 |
| 0.385572308 | -2.783684066 | 0.005374536 | 0.055898228 |
| 0.152954267 | 2.783541674 | 0.005376895 | 0.055898228 |
| 0.107944665 | 2.783535511 | 0.005376998 | 0.055898228 |
| 0.294429307 | 2.783059778 | 0.005384888 | 0.055965949 |
| 2.573267228 | -2.782471697 | 0.005394657 | 0.056036058 |
| 0.260808047 | 2.782464886 | 0.00539477 | 0.056036058 |

| | | | |
|---|---|---|---|
| 0.08095514 | -2.782356879 | 0.005396566 | 0.056036058 |
| 0.110873718 | -2.782242933 | 0.005398461 | 0.056036058 |
| 0.625836423 | -2.782239093 | 0.005398525 | 0.056036058 |
| 0.144284832 | 2.781740687 | 0.005406822 | 0.056107856 |
| 0.19417548 | -2.781344566 | 0.005413425 | 0.056153075 |
| 0.417426517 | 2.781313544 | 0.005413942 | 0.056153075 |
| 0.192168815 | 2.781053181 | 0.005418286 | 0.056183798 |
| 0.211302949 | -2.780631109 | 0.005425335 | 0.056232134 |
| 0.11503688 | 2.780608438 | 0.005425714 | 0.056232134 |
| 0.126407507 | 2.780405132 | 0.005429112 | 0.056252088 |
| 3.299543218 | -2.780327755 | 0.005430406 | 0.056252088 |
| 0.169381268 | 2.780024891 | 0.005435473 | 0.056290237 |
| 0.185951267 | 2.779265671 | 0.005448195 | 0.056407613 |
| 2.534131526 | 2.778656162 | 0.005458427 | 0.056499165 |
| 0.867400052 | 2.778031574 | 0.00546893 | 0.056593477 |
| 0.117643011 | 2.777916143 | 0.005470874 | 0.05659918 |
| 0.111654618 | 2.777728175 | 0.005474039 | 0.056617523 |
| 0.172161526 | 2.777625092 | 0.005475776 | 0.056621082 |
| 0.32190855 | -2.777434209 | 0.005478993 | 0.056627572 |
| 0.116256731 | -2.777369321 | 0.005480087 | 0.056627572 |
| 0.30812764 | 2.777332725 | 0.005480704 | 0.056627572 |
| 0.072021782 | -2.777257402 | 0.005481975 | 0.056627572 |
| 0.166819375 | -2.776911333 | 0.005487815 | 0.056673501 |
| 0.165487084 | -2.776522477 | 0.005494384 | 0.056713111 |
| 0.189610311 | -2.776443064 | 0.005495726 | 0.056713111 |
| 0.31918432 | 2.776436617 | 0.005495835 | 0.056713111 |
| 0.309259191 | 2.776004324 | 0.005503148 | 0.056774163 |
| 0.183827646 | 2.775733617 | 0.005507731 | 0.056790245 |
| 0.325926759 | 2.775648173 | 0.005509179 | 0.056790245 |
| 0.372710636 | 2.775646457 | 0.005509208 | 0.056790245 |
| 2.568513699 | 2.775582388 | 0.005510294 | 0.056790245 |
| 0.232215597 | -2.775329845 | 0.005514575 | 0.056819964 |
| 0.526294095 | 2.775116188 | 0.005518199 | 0.056842902 |
| 0.746178031 | -2.773467466 | 0.005546239 | 0.057117267 |
| 0.197951731 | -2.773077753 | 0.005552885 | 0.057171234 |
| 0.331884564 | -2.772798936 | 0.005557645 | 0.05720236 |
| 0.09008675 | 2.772735854 | 0.005558722 | 0.05720236 |
| 0.185544798 | 2.772244682 | 0.005567117 | 0.057274255 |
| 0.078705071 | 2.771947379 | 0.005572204 | 0.057312088 |
| 0.120246036 | 2.771486946 | 0.005580091 | 0.057378689 |
| 0.532557595 | 2.771370724 | 0.005582083 | 0.057384663 |
| 0.282656862 | 2.77090813 | 0.00559002 | 0.057451724 |
| 0.371240839 | 2.77073071 | 0.005593066 | 0.057461661 |
| 0.193105826 | 2.770687221 | 0.005593813 | 0.057461661 |
| 0.126039151 | 2.770568318 | 0.005595856 | 0.057468126 |

| | | | |
|---|---|---|---|
| 0.122515193 | 2.769588746 | 0.005612711 | 0.057626669 |
| 0.107612195 | 2.768919257 | 0.005624257 | 0.057730636 |
| 0.290787026 | -2.76829951 | 0.005634964 | 0.057825942 |
| 0.163046784 | -2.767994087 | 0.005640248 | 0.057865556 |
| 0.175661114 | 2.76785779 | 0.005642607 | 0.057874802 |
| 1.60864451 | -2.767777573 | 0.005643996 | 0.057874802 |
| 0.310280106 | -2.767529031 | 0.005648301 | 0.057898994 |
| 0.203484079 | -2.767476991 | 0.005649203 | 0.057898994 |
| 0.304676872 | 2.766470513 | 0.005666671 | 0.058063384 |
| 0.157922099 | 2.766329933 | 0.005669115 | 0.058073787 |
| 0.507634554 | -2.76556018 | 0.005682512 | 0.058196365 |
| 0.145159362 | 2.765445104 | 0.005684517 | 0.058202241 |
| 0.13449238 | 2.765307742 | 0.005686912 | 0.058203686 |
| 0.418549702 | -2.765272777 | 0.005687521 | 0.058203686 |
| 2.589107239 | 2.765012617 | 0.005692059 | 0.058232183 |
| 0.143838422 | -2.764948945 | 0.005693171 | 0.058232183 |
| 0.165511074 | 2.764522349 | 0.00570062 | 0.058293716 |
| 0.305524479 | -2.764269366 | 0.005705042 | 0.058324266 |
| 0.091252701 | 2.764140719 | 0.005707292 | 0.058332599 |
| 0.311570571 | -2.762530142 | 0.005735527 | 0.058606444 |
| 0.580766867 | -2.76191208 | 0.005746395 | 0.058702746 |
| 0.827540588 | 2.761017618 | 0.005762157 | 0.058848975 |
| 3.277791333 | -2.760869585 | 0.005764769 | 0.05886087 |
| 3.291911928 | -2.760785431 | 0.005766255 | 0.058861256 |
| 3.308872388 | -2.760674827 | 0.005768208 | 0.058866412 |
| 0.226341446 | 2.760456156 | 0.005772071 | 0.058891052 |
| 0.255250265 | 2.759872787 | 0.005782387 | 0.058981511 |
| 0.27390749 | 2.759604438 | 0.005787139 | 0.05901517 |
| 0.187523892 | -2.759117272 | 0.005795773 | 0.059088402 |
| 0.180549007 | -2.758993407 | 0.00579797 | 0.059090355 |
| 0.165549638 | -2.758942628 | 0.005798871 | 0.059090355 |
| 0.331070167 | -2.758507848 | 0.005806591 | 0.059154192 |
| 0.578942959 | -2.758086848 | 0.005814075 | 0.059215595 |
| 0.341014689 | -2.757989122 | 0.005815813 | 0.059218467 |
| 0.147028767 | -2.757055267 | 0.005832449 | 0.059368153 |
| 0.235058605 | 2.757000047 | 0.005833434 | 0.059368153 |
| 0.149818736 | -2.756814908 | 0.005836738 | 0.059386911 |
| 0.247288788 | 2.756534636 | 0.005841743 | 0.059422959 |
| 0.549224411 | 2.755837814 | 0.005854202 | 0.059534801 |
| 0.136156252 | 2.755352723 | 0.005862889 | 0.05960824 |
| 0.190978811 | -2.754709706 | 0.005874423 | 0.059710573 |
| 0.769533684 | -2.753780651 | 0.005891124 | 0.05986536 |
| 0.677986095 | -2.753430975 | 0.00589742 | 0.059914373 |
| 0.28440226 | -2.753151093 | 0.005902465 | 0.059944033 |
| 0.274033675 | -2.753105079 | 0.005903295 | 0.059944033 |

| | | | |
| --- | --- | --- | --- |
| 0.256809794 | -2.753023655 | 0.005904763 | 0.059944033 |
| 0.146162274 | 2.752888947 | 0.005907193 | 0.059953733 |
| 0.182149276 | -2.752372397 | 0.00591652 | 0.060033408 |
| 0.200494358 | 2.752183001 | 0.005919943 | 0.060041977 |
| 0.094764836 | 2.752087154 | 0.005921676 | 0.060041977 |
| 0.478489023 | 2.752080585 | 0.005921795 | 0.060041977 |
| 0.16915378 | 2.751581801 | 0.005930821 | 0.0601185 |
| 3.266350187 | -2.751215795 | 0.005937452 | 0.060170715 |
| 0.095879035 | -2.750902962 | 0.005943125 | 0.060213197 |
| 0.084129563 | 2.750542461 | 0.005949668 | 0.060264475 |
| 0.198158149 | -2.750191055 | 0.005956053 | 0.060296883 |
| 0.32542014 | -2.750119121 | 0.00595736 | 0.060296883 |
| 0.50418296 | 2.750053987 | 0.005958545 | 0.060296883 |
| 2.614242698 | -2.750039964 | 0.0059588 | 0.060296883 |
| 0.282594561 | -2.749943675 | 0.005960551 | 0.060299597 |
| 0.371740221 | 2.749676121 | 0.00596542 | 0.060333838 |
| 0.652620953 | 2.748592406 | 0.005985176 | 0.0605186 |
| 0.19463599 | -2.74817711 | 0.005992763 | 0.060580246 |
| 0.520540826 | 2.747740645 | 0.006000746 | 0.060641343 |
| 0.156771541 | 2.747683595 | 0.00600179 | 0.060641343 |
| 0.320763964 | -2.747149197 | 0.006011578 | 0.060703167 |
| 1.635923318 | 2.747099375 | 0.006012491 | 0.060703167 |
| 0.198659897 | 2.746963263 | 0.006014987 | 0.060703167 |
| 0.091155812 | 2.74687232 | 0.006016655 | 0.060703167 |
| 0.122372881 | -2.746864571 | 0.006016797 | 0.060703167 |
| 0.131664482 | 2.746860794 | 0.006016867 | 0.060703167 |
| 0.40095609 | -2.746739386 | 0.006019094 | 0.060710576 |
| 0.082160332 | 2.746451294 | 0.006024383 | 0.060748761 |
| 0.101542191 | -2.74637043 | 0.006025868 | 0.060748761 |
| 3.282481734 | -2.746036568 | 0.006032004 | 0.060795542 |
| 3.286112387 | -2.745558213 | 0.006040805 | 0.060869157 |
| 0.104931462 | 2.7448952 | 0.006053022 | 0.060977152 |
| 2.569348984 | 2.744567037 | 0.006059078 | 0.061023033 |
| 0.328776197 | -2.744252232 | 0.006064892 | 0.061066461 |
| 0.277984716 | -2.744039026 | 0.006068832 | 0.061091008 |
| 0.327721491 | -2.743857382 | 0.006072191 | 0.061109691 |
| 0.09899254 | 2.743635514 | 0.006076296 | 0.061135871 |
| 0.330099546 | -2.743268881 | 0.006083085 | 0.061189036 |
| 2.58830918 | -2.742673665 | 0.006094122 | 0.061284886 |
| 0.196000434 | 2.742479129 | 0.006097732 | 0.061306035 |
| 0.238498354 | -2.742001273 | 0.00610661 | 0.061380116 |
| 0.291235913 | 2.741357086 | 0.006118597 | 0.061485399 |
| 0.089157517 | -2.741216344 | 0.006121219 | 0.061496545 |
| 3.330149523 | -2.740758766 | 0.006129749 | 0.061567033 |
| 0.304045946 | -2.740588722 | 0.006132922 | 0.061574959 |

| | | | |
| --- | --- | --- | --- |
| 0.254165952 | 2.740554149 | 0.006133567 | 0.061574959 |
| 0.158629301 | -2.740128073 | 0.006141525 | 0.061639623 |
| 0.606238673 | -2.738856393 | 0.00616533 | 0.061833476 |
| 0.113381165 | -2.738784839 | 0.006166672 | 0.061833476 |
| 0.554802125 | 2.738751038 | 0.006167306 | 0.061833476 |
| 0.263912638 | 2.738744788 | 0.006167423 | 0.061833476 |
| 0.438358693 | -2.738690375 | 0.006168444 | 0.061833476 |
| 0.169265565 | 2.738514457 | 0.006171745 | 0.061851318 |
| 0.182721812 | -2.738355845 | 0.006174722 | 0.06186591 |
| 0.496287501 | -2.737841883 | 0.00618438 | 0.061947408 |
| 0.538392805 | -2.737443391 | 0.006191878 | 0.062007231 |
| 0.239921988 | 2.737179425 | 0.006196848 | 0.062030819 |
| 0.161863099 | -2.737156287 | 0.006197284 | 0.062030819 |
| 0.499612019 | -2.736654677 | 0.006206741 | 0.062110182 |
| 0.275055769 | -2.736257475 | 0.006214238 | 0.062169906 |
| 0.970602854 | -2.736117352 | 0.006216885 | 0.062181086 |
| 0.061595531 | 2.735800025 | 0.006222883 | 0.062225769 |
| 0.826727942 | -2.735311145 | 0.006232134 | 0.062302948 |
| 0.161806083 | 2.73501526 | 0.006237738 | 0.06234365 |
| 0.243276785 | 2.734863921 | 0.006240607 | 0.062356991 |
| 0.170954004 | -2.734611141 | 0.006245401 | 0.062388872 |
| 0.221678393 | -2.734533887 | 0.006246866 | 0.062388872 |
| 0.283200615 | 2.734267454 | 0.006251924 | 0.062424048 |
| 0.258690672 | 2.734017893 | 0.006256664 | 0.062456043 |
| 0.42495211 | -2.733861629 | 0.006259634 | 0.062470352 |
| 0.483745276 | -2.733578316 | 0.006265022 | 0.062508779 |
| 0.091214209 | 2.73268992 | 0.006281944 | 0.06266224 |
| 0.767459809 | 2.731270387 | 0.006309069 | 0.062914395 |
| 0.435894548 | 2.731205145 | 0.006310318 | 0.062914395 |
| 0.064877508 | 2.730789632 | 0.006318279 | 0.062978323 |
| 0.138995397 | -2.730437366 | 0.006325035 | 0.063030215 |
| 0.203576298 | 2.729696996 | 0.006339256 | 0.063156451 |
| 0.194300252 | -2.729166006 | 0.006349473 | 0.063242744 |
| 0.132884413 | 2.729037577 | 0.006351947 | 0.063251884 |
| 0.080166792 | 2.728124563 | 0.006369555 | 0.063411697 |
| 0.263954666 | 2.727261171 | 0.006386247 | 0.063562308 |
| 0.280816649 | -2.72674667 | 0.006396212 | 0.063645915 |
| 3.289952959 | -2.726606811 | 0.006398924 | 0.063657315 |
| 0.196914095 | -2.726220966 | 0.006406409 | 0.063716193 |
| 0.182121715 | -2.725976573 | 0.006411155 | 0.063747795 |
| 0.180132918 | 2.725438194 | 0.00642162 | 0.063836239 |
| 0.131672786 | 2.72519503 | 0.006426351 | 0.06386766 |
| 0.475708446 | 2.725021295 | 0.006429734 | 0.063885661 |
| 0.076395036 | 2.724923547 | 0.006431638 | 0.063888964 |
| 0.217806207 | -2.724268029 | 0.006444418 | 0.064000284 |

| | | | |
|---|---|---|---|
| 0.318298148 | 2.724120243 | 0.006447303 | 0.064013294 |
| 0.21256055 | 2.724009369 | 0.006449468 | 0.064019155 |
| 0.11574491 | 2.723836643 | 0.006452841 | 0.06403701 |
| 0.510848364 | 2.72374081 | 0.006454714 | 0.064039962 |
| 0.42555197 | 2.723405254 | 0.006461275 | 0.064089412 |
| 0.424329559 | -2.722678077 | 0.006475512 | 0.064214971 |
| 0.12379024 | 2.722180116 | 0.006485279 | 0.064296136 |
| 0.191180799 | -2.720262267 | 0.006523016 | 0.064654503 |
| 0.282465984 | 2.719245515 | 0.006543102 | 0.064837789 |
| 0.31417104 | -2.718558938 | 0.006556697 | 0.064956677 |
| 0.40010032 | 2.71819593 | 0.006563896 | 0.065012148 |
| 0.093630918 | 2.717918151 | 0.006569409 | 0.065043711 |
| 0.203843273 | -2.717874173 | 0.006570282 | 0.065043711 |
| 0.344327597 | -2.717205676 | 0.006583568 | 0.065159375 |
| 0.083926865 | 2.716857806 | 0.006590492 | 0.065212024 |
| 0.098159689 | 2.715759969 | 0.006612384 | 0.065412727 |
| 0.079999988 | 2.715167042 | 0.006624235 | 0.065514021 |
| 0.207124959 | 2.714750985 | 0.006632562 | 0.065580426 |
| 3.291554084 | -2.713642223 | 0.0066548 | 0.065784303 |
| 0.108818555 | -2.713451976 | 0.006658622 | 0.065806089 |
| 0.116756879 | -2.713348475 | 0.006660702 | 0.065810651 |
| 0.61945532 | 2.713099232 | 0.006665714 | 0.065844172 |
| 0.217338891 | 2.712922286 | 0.006669275 | 0.065863338 |
| 0.095324609 | 2.71281868 | 0.00667136 | 0.065867934 |
| 0.092300109 | 2.712420191 | 0.006679386 | 0.065925602 |
| 0.43884776 | -2.712354256 | 0.006680715 | 0.065925602 |
| 0.148587016 | -2.712287292 | 0.006682065 | 0.065925602 |
| 0.173966541 | 2.711584852 | 0.00669624 | 0.066049424 |
| 0.088969364 | -2.711281757 | 0.006702365 | 0.066089438 |
| 0.465893323 | -2.71122324 | 0.006703548 | 0.066089438 |
| 0.153941611 | -2.71093926 | 0.006709292 | 0.06613003 |
| 0.326990607 | -2.710765389 | 0.00671281 | 0.066148679 |
| 0.152851816 | -2.710681583 | 0.006714507 | 0.066149366 |
| 1.565041281 | 2.710525316 | 0.006717672 | 0.066164513 |
| 0.113862655 | -2.709805795 | 0.006732261 | 0.066280352 |
| 0.397631046 | 2.709784507 | 0.006732694 | 0.066280352 |
| 0.607121539 | 2.709567736 | 0.006737095 | 0.066307625 |
| 0.335032431 | -2.709001258 | 0.006748608 | 0.066404869 |
| 1.057817923 | -2.707126303 | 0.006786843 | 0.066764933 |
| 0.517174864 | 2.706728835 | 0.006794973 | 0.066822614 |
| 0.231397293 | -2.70667899 | 0.006795994 | 0.066822614 |
| 0.439687747 | 2.706097244 | 0.006807911 | 0.066919219 |
| 0.348647838 | 2.705952909 | 0.00681087 | 0.066919219 |
| 0.106599701 | -2.705911618 | 0.006811717 | 0.066919219 |
| 3.319047914 | 2.705839138 | 0.006813204 | 0.066919219 |

| | | | |
| --- | --- | --- | --- |
| 0.280861666 | -2.705798 | 0.006814048 | 0.066919219 |
| 0.263868664 | -2.705671363 | 0.006816647 | 0.066928574 |
| 0.18850969 | 2.705178467 | 0.00682677 | 0.067011787 |
| 0.436139373 | 2.704737007 | 0.006835849 | 0.067084705 |
| 0.544147758 | -2.703933176 | 0.006852407 | 0.067230974 |
| 0.642688301 | 2.703682101 | 0.006857586 | 0.067265558 |
| 0.311756125 | -2.703321379 | 0.006865033 | 0.067322366 |
| 0.162443031 | 2.702668627 | 0.006878528 | 0.067438439 |
| 0.111376852 | -2.70244757 | 0.006883104 | 0.06746703 |
| 0.081130596 | -2.701451168 | 0.006903762 | 0.067653204 |
| 0.228277939 | -2.701217437 | 0.006908616 | 0.067684456 |
| 0.120475602 | 2.700474186 | 0.006924071 | 0.067819532 |
| 0.265017825 | -2.699441413 | 0.006945598 | 0.068013882 |
| 0.200366487 | -2.699282709 | 0.006948912 | 0.068013882 |
| 0.420071982 | -2.699281756 | 0.006948932 | 0.068013882 |
| 0.171410372 | 2.699200916 | 0.00695062 | 0.068014033 |
| 0.313995853 | -2.699119274 | 0.006952325 | 0.068014352 |
| 0.091135621 | 2.698437939 | 0.006966573 | 0.068121417 |
| 0.177580008 | -2.698435657 | 0.00696662 | 0.068121417 |
| 0.109031186 | -2.697399728 | 0.006988333 | 0.068317296 |
| 0.041841628 | 2.697212604 | 0.006992261 | 0.068339269 |
| 0.13821038 | -2.697017616 | 0.006996357 | 0.068362864 |
| 1.243958541 | -2.696814046 | 0.007000635 | 0.068388232 |
| 0.192501276 | 2.696701751 | 0.007002996 | 0.068394864 |
| 2.603821262 | 2.695505653 | 0.007028189 | 0.068624421 |
| 0.191726207 | 2.695125064 | 0.007036222 | 0.068686362 |
| 2.660437461 | -2.694687717 | 0.007045463 | 0.068760064 |
| 0.19809987 | -2.694584279 | 0.00704765 | 0.068764905 |
| 0.224071745 | -2.694462902 | 0.007050217 | 0.06877345 |
| 0.254081794 | -2.694349092 | 0.007052626 | 0.068780439 |
| 0.249150189 | -2.694036353 | 0.007059246 | 0.0688285 |
| 3.291353315 | -2.693883952 | 0.007062475 | 0.068841973 |
| 0.122260824 | 2.69381129 | 0.007064015 | 0.068841973 |
| 1.649774905 | 2.693241601 | 0.007076097 | 0.068943197 |
| 0.12108196 | 2.693146044 | 0.007078126 | 0.068946438 |
| 0.420055658 | -2.693059668 | 0.00707996 | 0.068947785 |
| 0.087968166 | -2.692606792 | 0.007089583 | 0.069024965 |
| 0.216109125 | 2.692376009 | 0.007094491 | 0.069056216 |
| 0.105645325 | -2.692283277 | 0.007096464 | 0.069058889 |
| 0.611308921 | 2.691718161 | 0.007108499 | 0.069159452 |
| 0.449575779 | -2.691506155 | 0.007113019 | 0.069186868 |
| 0.108352843 | -2.691259576 | 0.007118279 | 0.06922147 |
| 0.276773398 | -2.691026615 | 0.007123251 | 0.069253263 |
| 0.134527772 | 2.690564071 | 0.007133134 | 0.069332763 |
| 0.081152006 | 2.689737842 | 0.007150817 | 0.06948803 |

| | | | |
|---|---|---|---|
| 0.242928496 | 2.689369398 | 0.007158715 | 0.069548159 |
| 0.362358627 | 2.689234055 | 0.007161619 | 0.069559744 |
| 0.337644468 | -2.688430531 | 0.007178877 | 0.069696451 |
| 0.290505225 | -2.688419151 | 0.007179122 | 0.069696451 |
| 0.207763306 | 2.687782254 | 0.007192828 | 0.069812847 |
| 0.312797954 | -2.687526798 | 0.007198333 | 0.069849596 |
| 0.212793585 | 2.68720501 | 0.007205271 | 0.069884963 |
| 0.169518629 | 2.687128574 | 0.007206921 | 0.069884963 |
| 0.31494621 | 2.687118684 | 0.007207134 | 0.069884963 |
| 0.381304133 | -2.686818974 | 0.007213604 | 0.069931019 |
| 0.06730279 | -2.686476867 | 0.007220995 | 0.069985985 |
| 0.143763378 | -2.686298081 | 0.00722486 | 0.07000676 |
| 0.235427471 | -2.685858493 | 0.007234372 | 0.070071306 |
| 0.157430919 | -2.685830951 | 0.007234968 | 0.070071306 |
| 0.594448169 | 2.685431485 | 0.007243622 | 0.070138414 |
| 0.332430763 | 2.685148097 | 0.007249767 | 0.070181201 |
| 0.131292021 | 2.685026207 | 0.007252412 | 0.070190089 |
| 0.186278668 | -2.684591336 | 0.007261854 | 0.070264744 |
| 1.512627012 | 2.684351286 | 0.007267071 | 0.070287469 |
| 0.092592492 | -2.68432417 | 0.00726766 | 0.070287469 |
| 0.196209975 | -2.68338478 | 0.007288108 | 0.070468468 |
| 0.094442224 | 2.683079553 | 0.007294764 | 0.070516048 |
| 0.15102295 | -2.681187235 | 0.007336146 | 0.070899218 |
| 0.123131606 | 2.680694216 | 0.007346962 | 0.070986875 |
| 0.191813548 | -2.680533548 | 0.00735049 | 0.071004088 |
| 2.042497344 | 2.68040492 | 0.007353315 | 0.071006007 |
| 0.10584979 | -2.680363864 | 0.007354217 | 0.071006007 |
| 0.583377163 | 2.680286031 | 0.007355928 | 0.071006007 |
| 0.372179038 | 2.680071336 | 0.007360647 | 0.071020775 |
| 0.284005005 | 2.68005752 | 0.007360951 | 0.071020775 |
| 0.152193413 | -2.679880779 | 0.007364839 | 0.071041425 |
| 3.302773236 | -2.679799768 | 0.007366621 | 0.071041765 |
| 1.315467517 | 2.679642771 | 0.007370077 | 0.071058235 |
| 0.486328813 | 2.678639476 | 0.007392194 | 0.071254579 |
| 0.184980706 | 2.678389467 | 0.007397714 | 0.071290892 |
| 0.657490292 | 2.677837044 | 0.007409926 | 0.071391651 |
| 0.289395891 | -2.677577768 | 0.007415664 | 0.071426042 |
| 2.625782925 | -2.677516995 | 0.007417009 | 0.071426042 |
| 1.465716684 | -2.675973528 | 0.007451253 | 0.071738822 |
| 0.221812032 | 2.67585282 | 0.007453937 | 0.071747674 |
| 3.324916977 | -2.675377575 | 0.007464513 | 0.071832466 |
| 0.118553248 | -2.674847605 | 0.007476323 | 0.071913025 |
| 0.1854765 | 2.674843161 | 0.007476422 | 0.071913025 |
| 3.325249635 | 2.673806728 | 0.007499566 | 0.072118578 |
| 1.537416303 | -2.673535569 | 0.007505632 | 0.072157514 |

| | | | |
|---|---|---|---|
| 0.08669339 | 2.673467086 | 0.007507164 | 0.072157514 |
| 0.107460711 | -2.673256951 | 0.007511869 | 0.072185668 |
| 0.229465523 | -2.672850014 | 0.007520987 | 0.072256211 |
| 0.128584007 | -2.672644751 | 0.00752559 | 0.072283353 |
| 0.094970338 | 2.672517631 | 0.007528442 | 0.072293667 |
| 0.134362882 | 2.671991296 | 0.00754026 | 0.072390061 |
| 0.582892079 | 2.671778127 | 0.007545052 | 0.072410971 |
| 0.067676219 | 2.671735934 | 0.007546 | 0.072410971 |
| 0.141373455 | -2.671463343 | 0.007552132 | 0.07245271 |
| 0.262241775 | 2.671351416 | 0.007554651 | 0.072459779 |
| 0.066818412 | 2.671046205 | 0.007561524 | 0.072508593 |
| 0.840855423 | 2.67033594 | 0.007577539 | 0.072645034 |
| 0.356884528 | -2.669951176 | 0.007586228 | 0.072711185 |
| 0.305231605 | -2.66986642 | 0.007588143 | 0.072712399 |
| 0.111894591 | 2.669597876 | 0.007594214 | 0.072753425 |
| 0.086883143 | 2.668027609 | 0.007629799 | 0.073077117 |
| 0.143246148 | 2.667455914 | 0.007642792 | 0.073184319 |
| 0.43048693 | -2.667055317 | 0.007651908 | 0.073254358 |
| 0.161361333 | 2.666295993 | 0.007669214 | 0.073402752 |
| 3.317599138 | 2.66607881 | 0.00767417 | 0.073432903 |
| 3.321585433 | 2.665720804 | 0.007682346 | 0.073493845 |
| 1.317461433 | 2.665397016 | 0.007689748 | 0.073547348 |
| 0.330690282 | -2.664570671 | 0.007708667 | 0.073710953 |
| 0.429664368 | 2.664416402 | 0.007712203 | 0.07372743 |
| 0.442705522 | -2.664002854 | 0.007721691 | 0.073800776 |
| 0.292139394 | -2.663569403 | 0.007731646 | 0.073878559 |
| 0.11269625 | -2.663434029 | 0.007734758 | 0.073890925 |
| 0.187649278 | -2.66317038 | 0.007740821 | 0.073931476 |
| 0.230153775 | -2.662957485 | 0.00774572 | 0.073960893 |
| 0.2472743 | 2.662870707 | 0.007747718 | 0.073962598 |
| 0.496900706 | -2.662599776 | 0.007753958 | 0.074004792 |
| 0.129670411 | -2.662326376 | 0.007760259 | 0.074041348 |
| 2.63996183 | 2.6622756 | 0.00776143 | 0.074041348 |
| 0.187441009 | -2.66162125 | 0.007776533 | 0.074155649 |
| 0.176114499 | -2.661598446 | 0.00777706 | 0.074155649 |
| 0.484120208 | 2.661220012 | 0.007785806 | 0.074221645 |
| 0.06571278 | 2.660545161 | 0.007801426 | 0.074353117 |
| 0.209359467 | 2.660183593 | 0.007809807 | 0.074415543 |
| 0.512104683 | -2.659982445 | 0.007814472 | 0.074442554 |
| 3.291652409 | 2.659743207 | 0.007820025 | 0.074477997 |
| 0.126174828 | 2.65960543 | 0.007823224 | 0.074491018 |
| 0.186737762 | -2.659388097 | 0.007828273 | 0.07452164 |
| 0.304105235 | 2.658994457 | 0.007837425 | 0.074586048 |
| 0.263373095 | -2.658939324 | 0.007838708 | 0.074586048 |
| 2.600350804 | 2.65854622 | 0.007847859 | 0.074647404 |

| | | | |
|---|---|---|---|
| 0.303466004 | -2.658504593 | 0.007848828 | 0.074647404 |
| 0.376624005 | -2.658403858 | 0.007851175 | 0.07465226 |
| 0.120165972 | 2.658077697 | 0.007858777 | 0.074705828 |
| 0.114018775 | -2.657852156 | 0.007864038 | 0.074705828 |
| 0.194864552 | 2.65780998 | 0.007865022 | 0.074705828 |
| 0.10037188 | -2.657781749 | 0.007865681 | 0.074705828 |
| 0.188401895 | -2.657768281 | 0.007865996 | 0.074705828 |
| 0.466504952 | -2.657178666 | 0.007879767 | 0.074819142 |
| 0.220564007 | 2.656227678 | 0.007902024 | 0.07501296 |
| 0.089366476 | 2.655873448 | 0.007910329 | 0.07507427 |
| 0.281901671 | 2.655380773 | 0.007921893 | 0.07516241 |
| 0.257137415 | -2.655244193 | 0.007925102 | 0.07516241 |
| 0.081233158 | 2.655241607 | 0.007925162 | 0.07516241 |
| 0.137958459 | -2.655010362 | 0.007930597 | 0.075188826 |
| 0.557232574 | 2.654965745 | 0.007931646 | 0.075188826 |
| 0.192184358 | 2.65430136 | 0.007947282 | 0.075319481 |
| 0.273884005 | -2.653927933 | 0.007956082 | 0.075385311 |
| 0.172758482 | -2.653602936 | 0.007963748 | 0.075438792 |
| 0.095552032 | -2.653531355 | 0.007965437 | 0.075438792 |
| 0.170536096 | -2.65309568 | 0.007975726 | 0.075518645 |
| 0.107573342 | 2.652950773 | 0.007979151 | 0.075533483 |
| 0.157186258 | -2.652616296 | 0.007987061 | 0.075590763 |
| 0.213666691 | -2.652419651 | 0.007991715 | 0.075617206 |
| 0.460286517 | -2.652321635 | 0.007994035 | 0.075621564 |
| 0.230473814 | -2.65188515 | 0.008004376 | 0.075701776 |
| 0.258318446 | -2.651194648 | 0.00802076 | 0.075836577 |
| 0.117951128 | 2.65112126 | 0.008022503 | 0.075836577 |
| 0.314926407 | -2.651048772 | 0.008024225 | 0.075836577 |
| 0.473800279 | 2.650912229 | 0.00802747 | 0.07584961 |
| 0.310368423 | 2.650602473 | 0.008034835 | 0.075901561 |
| 3.35403524 | 2.650282457 | 0.00804245 | 0.075948386 |
| 0.257944724 | -2.650194294 | 0.008044549 | 0.075948386 |
| 0.518511738 | -2.650095133 | 0.008046911 | 0.075948386 |
| 0.472213609 | 2.650080319 | 0.008047264 | 0.075948386 |
| 0.120490128 | 2.64942281 | 0.008062939 | 0.07607053 |
| 0.104253222 | -2.649380532 | 0.008063948 | 0.07607053 |
| 0.14047733 | 2.649244774 | 0.008067188 | 0.076083444 |
| 0.113164042 | -2.64908816 | 0.008070927 | 0.07610106 |
| 3.312903006 | -2.648785253 | 0.008078164 | 0.076151637 |
| 0.158511023 | -2.648400456 | 0.008087366 | 0.076220709 |
| 0.526190455 | -2.648102503 | 0.008094498 | 0.076270241 |
| 0.461933006 | -2.647700882 | 0.00810412 | 0.07634321 |
| 0.575344525 | -2.647107756 | 0.008118348 | 0.07645953 |
| 0.194705779 | 2.646926994 | 0.008122689 | 0.076482695 |
| 0.285794154 | -2.645815844 | 0.008149417 | 0.076704879 |

| | | | |
|---|---|---|---|
| 0.311472325 | 2.64578921 | 0.008150059 | 0.076704879 |
| 0.144209636 | -2.645275026 | 0.008162454 | 0.076803766 |
| 0.212672727 | 2.644977724 | 0.00816963 | 0.076853493 |
| 3.344900847 | -2.644728045 | 0.00817566 | 0.076892428 |
| 0.094586402 | 2.6445017 | 0.00818113 | 0.07691676 |
| 0.347219548 | -2.644464443 | 0.00818203 | 0.07691676 |
| 0.762756297 | -2.644149356 | 0.008189651 | 0.076970604 |
| 0.167711738 | -2.643062377 | 0.00821599 | 0.077200303 |
| 1.495340386 | -2.642290995 | 0.008234727 | 0.077358488 |
| 0.162335303 | -2.641685421 | 0.008249464 | 0.077479025 |
| 0.187917531 | -2.641369526 | 0.00825716 | 0.077533402 |
| 0.31691284 | -2.641258347 | 0.008259871 | 0.077540944 |
| 0.072539278 | -2.64097687 | 0.008266736 | 0.07758748 |
| 0.662190073 | 2.640604174 | 0.008275835 | 0.077654946 |
| 0.292594968 | -2.640160365 | 0.008286681 | 0.077738776 |
| 0.249451654 | 2.640004683 | 0.008290488 | 0.077756555 |
| 0.149272091 | -2.638768955 | 0.008320767 | 0.078022541 |
| 0.12598036 | -2.638516741 | 0.008326959 | 0.0780626 |
| 0.61619081 | -2.637350682 | 0.00835564 | 0.078298959 |
| 0.783127506 | -2.637335143 | 0.008356023 | 0.078298959 |
| 0.186197256 | -2.637211197 | 0.008359077 | 0.078309528 |
| 0.405344321 | -2.636889098 | 0.008367018 | 0.078365866 |
| 0.249762742 | -2.636208209 | 0.008383827 | 0.078505215 |
| 0.123263472 | 2.636098293 | 0.008386543 | 0.078512568 |
| 0.428355616 | -2.635469504 | 0.008402098 | 0.078640074 |
| 0.36700109 | -2.635311064 | 0.008406021 | 0.078643452 |
| 0.324192499 | -2.635298707 | 0.008406327 | 0.078643452 |
| 1.534788806 | -2.634881579 | 0.008416664 | 0.078667754 |
| 1.534788806 | -2.634881579 | 0.008416664 | 0.078667754 |
| 1.534788806 | -2.634881579 | 0.008416664 | 0.078667754 |
| 1.534788806 | -2.634881579 | 0.008416664 | 0.078667754 |
| 0.26395734 | -2.634582874 | 0.008424074 | 0.078718912 |
| 3.363429103 | -2.634404474 | 0.008428502 | 0.078742192 |
| 0.18235604 | 2.633947072 | 0.008439864 | 0.078822769 |
| 0.316268839 | 2.633901228 | 0.008441004 | 0.078822769 |
| 0.136589353 | -2.632621667 | 0.008472867 | 0.079102142 |
| 0.209939525 | 2.632354748 | 0.008479527 | 0.079146148 |
| 3.336492212 | -2.631702529 | 0.008495821 | 0.079267556 |
| 0.181844012 | -2.631678032 | 0.008496434 | 0.079267556 |
| 0.827982686 | 2.631237806 | 0.008507448 | 0.079352107 |
| 0.260880418 | -2.631156327 | 0.008509488 | 0.079352931 |
| 0.190131687 | -2.630771101 | 0.008519139 | 0.07940268 |
| 0.135363005 | -2.630712859 | 0.008520599 | 0.07940268 |
| 0.294522762 | 2.630683471 | 0.008521336 | 0.07940268 |
| 0.095901097 | 2.630631661 | 0.008522635 | 0.07940268 |

| | | | |
| --- | --- | --- | --- |
| 0.276846606 | -2.629972047 | 0.008539189 | 0.079538681 |
| 0.07150346 | -2.629747982 | 0.008544819 | 0.07957289 |
| 0.275756007 | -2.629541396 | 0.008550012 | 0.079603022 |
| 0.390166637 | 2.629213645 | 0.008558258 | 0.079651811 |
| 0.163065096 | 2.629177362 | 0.008559171 | 0.079651811 |
| 0.511931563 | 2.628778176 | 0.008569224 | 0.079727117 |
| 0.119901908 | 2.628663931 | 0.008572103 | 0.079735657 |
| 0.141325289 | -2.627733615 | 0.00859558 | 0.079919479 |
| 0.181047457 | -2.627711508 | 0.008596138 | 0.079919479 |
| 0.161569216 | -2.627587035 | 0.008599284 | 0.079919479 |
| 0.562561791 | 2.627569489 | 0.008599728 | 0.079919479 |
| 0.66199824 | 2.626460325 | 0.008627805 | 0.080162088 |
| 0.199095323 | -2.626045032 | 0.008638339 | 0.080241622 |
| 0.121204077 | 2.625770804 | 0.008645301 | 0.080287949 |
| 0.298964655 | 2.625399043 | 0.008654747 | 0.08035732 |
| 0.210771106 | 2.624586008 | 0.008675438 | 0.080527619 |
| 0.220118634 | -2.624522732 | 0.00867705 | 0.080527619 |
| 0.128937982 | 2.624272999 | 0.008683415 | 0.080568303 |
| 0.133382516 | -2.62406076 | 0.008688828 | 0.080600133 |
| 0.117735408 | 2.623858093 | 0.008694 | 0.080629711 |
| 0.223658945 | 2.623533152 | 0.008702298 | 0.080688259 |
| 0.297290446 | -2.622832863 | 0.008720204 | 0.080835853 |
| 0.169135237 | 2.622097879 | 0.008739033 | 0.080991322 |
| 0.165025231 | -2.622006317 | 0.008741381 | 0.080991322 |
| 2.645207001 | 2.621945102 | 0.008742951 | 0.080991322 |
| 0.119812667 | 2.621755957 | 0.008747805 | 0.081017823 |
| 0.881207257 | -2.621601407 | 0.008751772 | 0.081036108 |
| 0.223846383 | 2.621357362 | 0.00875804 | 0.081068589 |
| 0.381207367 | -2.621309588 | 0.008759268 | 0.081068589 |
| 0.40746356 | -2.621042178 | 0.008766142 | 0.081113742 |
| 0.127799983 | 2.620750971 | 0.008773632 | 0.081164585 |
| 1.353885385 | -2.62004691 | 0.008791767 | 0.081305148 |
| 0.184771118 | 2.620005828 | 0.008792826 | 0.081305148 |
| 0.122438466 | -2.61980322 | 0.008798052 | 0.081318002 |
| 0.069048971 | 2.619750191 | 0.00879942 | 0.081318002 |
| 0.094260684 | 2.619719313 | 0.008800217 | 0.081318002 |
| 0.430873771 | -2.619619792 | 0.008802785 | 0.081323252 |
| 0.503820079 | 2.619390481 | 0.008808705 | 0.081359459 |
| 0.322638339 | 2.618807601 | 0.00882377 | 0.08148009 |
| 1.047136908 | -2.618580864 | 0.008829636 | 0.081513203 |
| 3.361247695 | 2.618514049 | 0.008831365 | 0.081513203 |
| 2.661096721 | 2.618006629 | 0.008844509 | 0.081615986 |
| 1.613896994 | -2.617894935 | 0.008847404 | 0.081624179 |
| 0.552277767 | -2.617735908 | 0.008851528 | 0.0816437 |
| 0.110886529 | 2.616437035 | 0.008885275 | 0.081936383 |

| | | | |
|---|---|---|---|
| 0.101738802 | 2.615977485 | 0.008897242 | 0.082028137 |
| 0.135866835 | 2.615218993 | 0.008917026 | 0.082191896 |
| 0.077614315 | 2.614954515 | 0.008923934 | 0.082235874 |
| 0.728516188 | -2.614738311 | 0.008929584 | 0.082235874 |
| 0.728516188 | -2.614738311 | 0.008929584 | 0.082235874 |
| 0.103977631 | 2.614726696 | 0.008929888 | 0.082235874 |
| 0.352023085 | 2.61413917 | 0.008945259 | 0.082358774 |
| 0.366529517 | 2.61378819 | 0.008954453 | 0.082424756 |
| 0.072570953 | -2.613635968 | 0.008958443 | 0.08244282 |
| 0.243956161 | 2.613306131 | 0.008967094 | 0.08250376 |
| 0.151599985 | -2.613035961 | 0.008974186 | 0.082550328 |
| 1.227121913 | -2.612758192 | 0.008981482 | 0.082598758 |
| 0.357111156 | 2.612665173 | 0.008983927 | 0.082602556 |
| 0.219012517 | 2.612371818 | 0.00899164 | 0.082654785 |
| 0.262105515 | 2.612201872 | 0.008996112 | 0.082660038 |
| 1.816962267 | 2.612195552 | 0.008996278 | 0.082660038 |
| 0.519602548 | -2.611873119 | 0.009004767 | 0.082719341 |
| 0.190746473 | 2.611739966 | 0.009008274 | 0.08273287 |
| 0.191570723 | 2.611603695 | 0.009011865 | 0.082747159 |
| 0.098181784 | -2.611309139 | 0.009019632 | 0.082799773 |
| 0.489029192 | -2.610670229 | 0.009036499 | 0.082935882 |
| 0.147166112 | 2.610372184 | 0.009044376 | 0.08298945 |
| 0.095623682 | 2.609661374 | 0.009063189 | 0.083143305 |
| 0.30270812 | -2.609553974 | 0.009066034 | 0.083150648 |
| 1.804068229 | -2.609195093 | 0.009075548 | 0.083201564 |
| 2.775142908 | -2.609162475 | 0.009076414 | 0.083201564 |
| 0.076427256 | -2.609038819 | 0.009079694 | 0.083201564 |
| 0.353979494 | 2.609035915 | 0.009079771 | 0.083201564 |
| 0.096430052 | 2.608836937 | 0.009085052 | 0.083231198 |
| 0.116355167 | -2.608554913 | 0.009092542 | 0.08328105 |
| 0.252592762 | -2.608358502 | 0.009097762 | 0.083310088 |
| 0.081991155 | -2.608097425 | 0.009104704 | 0.083354885 |
| 0.452800639 | -2.607620219 | 0.009117405 | 0.083452374 |
| 0.087316246 | 2.607494654 | 0.009120749 | 0.083464198 |
| 0.207612577 | 2.607280927 | 0.009126445 | 0.083497524 |
| 0.818780009 | 2.60669258 | 0.00914214 | 0.083613702 |
| 0.093216041 | 2.606650759 | 0.009143256 | 0.083613702 |
| 0.917499802 | -2.606152273 | 0.009156574 | 0.083716664 |
| 0.174354891 | 2.605939967 | 0.009162252 | 0.083735856 |
| 3.368196055 | -2.605919751 | 0.009162793 | 0.083735856 |
| 0.108472546 | 2.605506758 | 0.009173846 | 0.08379363 |
| 0.080286768 | 2.605486071 | 0.0091744 | 0.08379363 |
| 0.096167631 | 2.605361103 | 0.009177748 | 0.08379363 |
| 0.45254623 | -2.605338663 | 0.009178349 | 0.08379363 |
| 0.181497652 | -2.605298711 | 0.009179419 | 0.08379363 |

| | | | |
|---|---|---|---|
| 0.100803101 | 2.604351423 | 0.009204832 | 0.084006748 |
| 0.202370799 | -2.603949569 | 0.009215632 | 0.084085562 |
| 2.657679457 | 2.603876216 | 0.009217604 | 0.084085562 |
| 0.420922789 | -2.603678749 | 0.009222916 | 0.084115146 |
| 0.212572771 | -2.603436118 | 0.009229447 | 0.084146491 |
| 0.245535603 | -2.603346249 | 0.009231867 | 0.084146491 |
| 3.370453262 | -2.60323595 | 0.009234837 | 0.084146491 |
| 0.202768404 | -2.603184507 | 0.009236223 | 0.084146491 |
| 0.45039189 | 2.603166772 | 0.009236701 | 0.084146491 |
| 0.182989256 | -2.602342484 | 0.009258934 | 0.084330136 |
| 0.12551138 | 2.602038983 | 0.009267132 | 0.0843859 |
| 0.238573166 | 2.601878441 | 0.009271471 | 0.084406508 |
| 0.141067567 | -2.601797791 | 0.009273651 | 0.084407459 |
| 0.224606658 | -2.60165888 | 0.009277408 | 0.084422752 |
| 0.675205909 | 2.600905914 | 0.009297795 | 0.084589338 |
| 0.53080036 | -2.600701051 | 0.009303349 | 0.084620929 |
| 0.237419588 | 2.600265296 | 0.009315172 | 0.084709515 |
| 0.100602786 | 2.59964703 | 0.009331969 | 0.084843292 |
| 0.10027705 | -2.59948555 | 0.009336361 | 0.084857862 |
| 0.407657535 | -2.599434637 | 0.009337746 | 0.084857862 |
| 0.70434483 | -2.599078633 | 0.009347436 | 0.084926938 |
| 0.200931535 | -2.59897351 | 0.009350299 | 0.08493397 |
| 0.092311309 | 2.598793277 | 0.009355209 | 0.084959593 |
| 0.262922528 | 2.598377125 | 0.009366556 | 0.085032775 |
| 0.372708177 | -2.598344343 | 0.00936745 | 0.085032775 |
| 0.292623551 | 2.597312942 | 0.009395628 | 0.085259287 |
| 0.162666556 | 2.597238498 | 0.009397665 | 0.085259287 |
| 0.878811628 | -2.597200862 | 0.009398695 | 0.085259287 |
| 0.473370842 | 2.596959386 | 0.009405304 | 0.085283117 |
| 0.286034532 | -2.596951635 | 0.009405517 | 0.085283117 |
| 1.305148615 | -2.596329485 | 0.009422566 | 0.085418661 |
| 0.446244836 | 2.595974482 | 0.009432307 | 0.085478374 |
| 1.431911292 | -2.595936202 | 0.009433358 | 0.085478374 |
| 0.14143365 | 2.594880378 | 0.009462385 | 0.085712404 |
| 0.567505945 | 2.594843434 | 0.009463402 | 0.085712404 |
| 0.079390035 | 2.594481152 | 0.009473381 | 0.085758714 |
| 0.095078717 | 2.594458162 | 0.009474014 | 0.085758714 |
| 0.526503234 | 2.594417393 | 0.009475138 | 0.085758714 |
| 1.585237587 | -2.594351595 | 0.009476952 | 0.085758714 |
| 0.056065682 | 2.594070678 | 0.009484699 | 0.085799365 |
| 0.142818788 | 2.594015785 | 0.009486213 | 0.085799365 |
| 0.092637732 | 2.593959193 | 0.009487775 | 0.085799365 |
| 0.214611278 | 2.5932842 | 0.009506418 | 0.08594884 |
| 0.082084933 | 2.593085767 | 0.009511905 | 0.085979328 |
| 0.060142828 | -2.59293453 | 0.009516088 | 0.08599017 |

| | | | |
|---|---|---|---|
| 0.41031838 | 2.592824133 | 0.009519143 | 0.08599017 |
| 0.17677684 | -2.592813094 | 0.009519449 | 0.08599017 |
| 0.188689346 | -2.592153988 | 0.009537707 | 0.086120535 |
| 0.144552438 | -2.592139191 | 0.009538117 | 0.086120535 |
| 0.134650776 | 2.591514093 | 0.009555463 | 0.086257994 |
| 0.074129823 | 2.590992379 | 0.009569961 | 0.086369695 |
| 0.094552624 | 2.590696172 | 0.009578201 | 0.086408312 |
| 0.192361238 | -2.590648804 | 0.00957952 | 0.086408312 |
| 0.294370473 | -2.59060943 | 0.009580616 | 0.086408312 |
| 0.140332581 | 2.59005924 | 0.009595942 | 0.086527345 |
| 0.567919123 | 2.589764615 | 0.009604158 | 0.086582227 |
| 2.659907346 | 2.589481368 | 0.009612062 | 0.086634279 |
| 0.149083471 | -2.589144015 | 0.009621485 | 0.086699983 |
| 0.082973927 | -2.588744105 | 0.009632665 | 0.086764107 |
| 0.199332776 | -2.588736807 | 0.009632869 | 0.086764107 |
| 0.125763636 | -2.588644075 | 0.009635463 | 0.086768251 |
| 0.675083895 | -2.588496499 | 0.009639593 | 0.086774272 |
| 0.266048389 | 2.58842267 | 0.009641659 | 0.086774272 |
| 0.096472605 | 2.588391411 | 0.009642534 | 0.086774272 |
| 0.153142452 | -2.587616588 | 0.009664248 | 0.086950435 |
| 0.159815433 | 2.58739725 | 0.009670403 | 0.086986561 |
| 0.085498829 | 2.587182014 | 0.009676446 | 0.087019774 |
| 3.355554515 | -2.587113302 | 0.009678376 | 0.087019774 |
| 0.062906026 | 2.58699128 | 0.009681804 | 0.08703135 |
| 0.251614886 | 2.586340825 | 0.009700096 | 0.087176505 |
| 0.082419791 | 2.585887517 | 0.009712862 | 0.087271945 |
| 3.356111087 | -2.585553169 | 0.009722288 | 0.087337334 |
| 0.874906359 | -2.585079142 | 0.009735665 | 0.087438184 |
| 0.182691456 | 2.584775664 | 0.009744238 | 0.08749585 |
| 0.305090543 | 2.584600256 | 0.009749196 | 0.087521041 |
| 0.106664877 | 2.584497749 | 0.009752094 | 0.087527736 |
| 0.379823337 | 2.583597021 | 0.009777596 | 0.087737256 |
| 0.156555833 | -2.583350276 | 0.009784593 | 0.087775631 |
| 0.279351519 | -2.583225181 | 0.009788141 | 0.087775631 |
| 0.305336611 | -2.583217851 | 0.009788349 | 0.087775631 |
| 0.282866928 | -2.583028657 | 0.009793719 | 0.087804414 |
| 0.564285744 | -2.582802449 | 0.009800142 | 0.087836472 |
| 0.499977125 | -2.582750589 | 0.009801615 | 0.087836472 |
| 2.708169159 | 2.582280346 | 0.009814982 | 0.087924516 |
| 0.242435885 | 2.58225281 | 0.009815765 | 0.087924516 |
| 0.157685562 | -2.582149181 | 0.009818713 | 0.087931551 |
| 3.367862072 | -2.581603254 | 0.009834257 | 0.088051357 |
| 0.383349433 | -2.580879874 | 0.009854887 | 0.088216641 |
| 0.504586324 | -2.580408259 | 0.009868357 | 0.088317779 |
| 0.380324749 | -2.580260569 | 0.009872579 | 0.088336118 |

| | | | |
|---|---|---|---|
| 0.080175411 | 2.579546643 | 0.00989301 | 0.088492176 |
| 1.619459754 | 2.57949904 | 0.009894373 | 0.088492176 |
| 0.598407584 | -2.579370725 | 0.00989805 | 0.088505588 |
| 0.844416037 | -2.579170801 | 0.00990378 | 0.088537359 |
| 0.250965529 | -2.578935764 | 0.009910521 | 0.088563841 |
| 0.298901465 | -2.578915617 | 0.009911099 | 0.088563841 |
| 0.110330671 | 2.578580495 | 0.009920718 | 0.088630315 |
| 0.086504844 | 2.578232992 | 0.009930701 | 0.088700012 |
| 0.276207147 | -2.577936304 | 0.009939232 | 0.088756706 |
| 0.174733492 | -2.577634366 | 0.00994792 | 0.08880463 |
| 3.353081304 | 2.577597995 | 0.009948967 | 0.08880463 |
| 3.356702408 | -2.577313936 | 0.009957147 | 0.088858141 |
| 0.559936876 | -2.577193725 | 0.009960611 | 0.088861175 |
| 0.146314906 | 2.577150441 | 0.009961858 | 0.088861175 |
| 0.083509498 | -2.577035735 | 0.009965165 | 0.088871171 |
| 0.179914557 | -2.576938579 | 0.009967966 | 0.088876659 |
| 0.223524093 | -2.57676737 | 0.009972904 | 0.088883102 |
| 0.101257126 | 2.576761943 | 0.009973061 | 0.088883102 |
| 0.63511506 | 2.575996961 | 0.009995152 | 0.089060467 |
| 0.154338703 | 2.575438627 | 0.010011304 | 0.089184836 |
| 0.108619357 | 2.575175639 | 0.01001892 | 0.089233128 |
| 0.125915052 | -2.574946983 | 0.010025545 | 0.089248566 |
| 3.350280839 | -2.574924251 | 0.010026204 | 0.089248566 |
| 0.290308527 | -2.574888581 | 0.010027238 | 0.089248566 |
| 0.105730131 | 2.574811669 | 0.010029468 | 0.089248876 |
| 0.223278267 | -2.574088484 | 0.010050457 | 0.08939706 |
| 0.211876609 | -2.574034621 | 0.010052021 | 0.08939706 |
| 0.261323878 | -2.574010687 | 0.010052717 | 0.08939706 |
| 0.2524724 | -2.573491499 | 0.010067812 | 0.089508382 |
| 0.130013796 | 2.573428747 | 0.010069638 | 0.089508382 |
| 0.170004996 | -2.573163966 | 0.010077345 | 0.089557313 |
| 0.108244445 | 2.573071398 | 0.010080041 | 0.089561694 |
| 0.305889867 | -2.572744923 | 0.010089554 | 0.089626629 |
| 0.16523569 | 2.572584734 | 0.010094224 | 0.08964853 |
| 0.29736011 | -2.572260221 | 0.010103692 | 0.089713016 |
| 0.176015134 | -2.572028894 | 0.010110445 | 0.089753381 |
| 0.197720024 | 2.571403707 | 0.010128718 | 0.089895964 |
| 0.096186562 | -2.571168507 | 0.0101356 | 0.08993741 |
| 0.185439998 | -2.570848106 | 0.010144981 | 0.090001014 |
| 0.286692305 | 2.570297137 | 0.010161132 | 0.090123301 |
| 0.450676484 | 2.570226686 | 0.010163199 | 0.090123301 |
| 0.171362358 | -2.569515467 | 0.010184085 | 0.090274006 |
| 0.287706334 | -2.569496761 | 0.010184634 | 0.090274006 |
| 0.591601116 | 2.569312003 | 0.010190067 | 0.090302469 |
| 0.304135664 | 2.569177748 | 0.010194015 | 0.090306211 |

| | | | |
| --- | --- | --- | --- |
| 0.108822876 | 2.569146624 | 0.010194931 | 0.090306211 |
| 0.216830119 | 2.567576719 | 0.010241212 | 0.090696409 |
| 0.060906363 | 2.567430298 | 0.010245539 | 0.090714962 |
| 0.164843771 | -2.567350091 | 0.010247909 | 0.090716195 |
| 0.201116164 | -2.567235526 | 0.010251296 | 0.090726421 |
| 1.024434974 | -2.567151643 | 0.010253776 | 0.090728623 |
| 0.200614234 | 2.566798136 | 0.010264235 | 0.090801404 |
| 0.324063468 | 2.566666576 | 0.010268129 | 0.090816098 |
| 0.130109505 | -2.566375756 | 0.010276743 | 0.090872517 |
| 0.194457014 | -2.566013752 | 0.010287475 | 0.090947631 |
| 0.555672026 | -2.565428349 | 0.01030485 | 0.091081435 |
| 0.332556294 | 2.565039454 | 0.010316407 | 0.091163767 |
| 0.28686072 | -2.564621422 | 0.010328843 | 0.091237812 |
| 0.153140812 | 2.56460693 | 0.010329275 | 0.091237812 |
| 0.115310265 | 2.563688991 | 0.01035663 | 0.091459571 |
| 0.258563131 | -2.563530561 | 0.010361358 | 0.091481452 |
| 0.52538879 | -2.563157248 | 0.010372506 | 0.091542961 |
| 0.091089253 | -2.563146484 | 0.010372827 | 0.091542961 |
| 0.146330707 | -2.562772135 | 0.010384017 | 0.091621827 |
| 0.148952169 | 2.56247412 | 0.010392933 | 0.091680599 |
| 0.217754053 | -2.562397761 | 0.010395219 | 0.09168087 |
| 0.568968592 | -2.562021286 | 0.010406494 | 0.091749598 |
| 0.087867317 | 2.561982881 | 0.010407645 | 0.091749598 |
| 0.225496044 | -2.561904794 | 0.010409985 | 0.091749598 |
| 0.232617447 | 2.561836304 | 0.010412038 | 0.091749598 |
| 0.299917522 | 2.561692787 | 0.010416341 | 0.091767627 |
| 0.182187314 | -2.560995511 | 0.01043727 | 0.091932093 |
| 0.118216348 | 2.560334395 | 0.010457149 | 0.092087234 |
| 0.189701904 | -2.559823536 | 0.010472532 | 0.092202734 |
| 0.385141997 | -2.55835365 | 0.010516908 | 0.092573379 |
| 3.340890978 | 2.558081267 | 0.010525149 | 0.09262587 |
| 0.39091583 | -2.557231442 | 0.010550899 | 0.092812965 |
| 0.078036896 | -2.557228958 | 0.010550975 | 0.092812965 |
| 0.07062402 | 2.557046883 | 0.010556499 | 0.092841473 |
| 3.344689891 | 2.556574313 | 0.010570849 | 0.092947573 |
| 0.502240215 | -2.556410537 | 0.010575826 | 0.092956182 |
| 0.126356485 | -2.556391638 | 0.010576401 | 0.092956182 |
| 0.990943367 | -2.555940401 | 0.010590126 | 0.093056695 |
| 0.598707852 | 2.555728722 | 0.010596569 | 0.093093198 |
| 1.492174798 | 2.555633721 | 0.010599463 | 0.093098499 |
| 0.1372101 | -2.555026934 | 0.010617958 | 0.093240808 |
| 0.44034305 | -2.554901624 | 0.010621781 | 0.09325424 |
| 0.17251336 | 2.554475307 | 0.010634797 | 0.093321478 |
| 0.109566476 | -2.554423963 | 0.010636366 | 0.093321478 |
| 3.384524318 | -2.554405826 | 0.01063692 | 0.093321478 |

| | | | |
|---|---|---|---|
| 0.157781183 | 2.554350156 | 0.010638621 | 0.093321478 |
| 0.543066104 | -2.554144513 | 0.010644907 | 0.093356473 |
| 3.356791767 | 2.553875161 | 0.010653144 | 0.093408572 |
| 0.088114239 | -2.553329237 | 0.010669858 | 0.093515241 |
| 1.576257231 | -2.553288004 | 0.010671122 | 0.093515241 |
| 0.109238867 | -2.553252488 | 0.01067221 | 0.093515241 |
| 1.582948399 | 2.553120795 | 0.010676246 | 0.09353045 |
| 3.384345474 | 2.55286559 | 0.010684072 | 0.093578843 |
| 0.423430835 | -2.55255403 | 0.010693632 | 0.093642408 |
| 0.190599283 | -2.552413005 | 0.010697962 | 0.093660152 |
| 0.113996658 | 2.552179657 | 0.01070513 | 0.093702731 |
| 0.810604882 | -2.551918574 | 0.010713155 | 0.093752791 |
| 3.366793251 | -2.551307715 | 0.010731953 | 0.093897079 |
| 0.17007873 | -2.550704992 | 0.010750528 | 0.094031285 |
| 0.176302284 | -2.550659962 | 0.010751917 | 0.094031285 |
| 3.384535108 | -2.550432433 | 0.010758938 | 0.094052877 |
| 0.206571133 | 2.55039658 | 0.010760044 | 0.094052877 |
| 0.155203226 | 2.550355067 | 0.010761326 | 0.094052877 |
| 0.1675528 | -2.550277256 | 0.010763728 | 0.094053655 |
| 0.422569429 | -2.549719559 | 0.01078096 | 0.094183989 |
| 0.467847628 | -2.549510796 | 0.010787417 | 0.094218024 |
| 0.323581976 | 2.549443769 | 0.010789491 | 0.094218024 |
| 3.354142473 | 2.549236347 | 0.010795911 | 0.094253842 |
| 0.084266305 | 2.548713592 | 0.010812105 | 0.094374965 |
| 0.224631094 | -2.548571548 | 0.01081651 | 0.094393142 |
| 0.190800918 | 2.548224681 | 0.010827271 | 0.094452366 |
| 3.384541207 | -2.548203064 | 0.010827942 | 0.094452366 |
| 0.565769755 | -2.547918697 | 0.010836772 | 0.094509114 |
| 0.298527087 | -2.547114935 | 0.010861765 | 0.094695913 |
| 0.365024658 | 2.5470801 | 0.01086285 | 0.094695913 |
| 0.267659019 | -2.546104295 | 0.010893264 | 0.094940689 |
| 0.150914529 | 2.545987616 | 0.010896905 | 0.094952075 |
| 0.252500486 | 2.545711091 | 0.010905541 | 0.095006957 |
| 0.532097471 | -2.545487566 | 0.010912525 | 0.095047438 |
| 0.595680823 | -2.545162458 | 0.010922691 | 0.095087419 |
| 0.14477791 | 2.545092898 | 0.010924867 | 0.095087419 |
| 0.504906424 | 2.545080689 | 0.010925249 | 0.095087419 |
| 0.133893468 | 2.545041662 | 0.01092647 | 0.095087419 |
| 0.114188927 | 2.544747211 | 0.010935687 | 0.095147266 |
| 3.384364891 | 2.544421714 | 0.010945884 | 0.095213924 |
| 0.136428216 | 2.544351788 | 0.010948076 | 0.095213924 |
| 0.170536513 | -2.544231596 | 0.010951844 | 0.095213924 |
| 0.154873419 | -2.544203803 | 0.010952716 | 0.095213924 |
| 0.22398586 | -2.543593389 | 0.010971872 | 0.095360065 |
| 0.366174356 | 2.543220033 | 0.010983604 | 0.095441625 |

| | | | |
|---|---|---|---|
| 0.624986773 | -2.542946573 | 0.010992204 | 0.095493245 |
| 0.160474169 | 2.542881789 | 0.010994242 | 0.095493245 |
| 0.203154743 | -2.542766186 | 0.01099788 | 0.09550444 |
| 0.207123336 | -2.542192912 | 0.011015935 | 0.095640808 |
| 0.16825722 | -2.541901737 | 0.011025116 | 0.095700082 |
| 0.114066378 | -2.541660398 | 0.011032731 | 0.095745738 |
| 3.384560212 | -2.541328999 | 0.011043195 | 0.095795909 |
| 0.709860908 | 2.541328064 | 0.011043225 | 0.095795909 |
| 0.139150313 | -2.541136186 | 0.011049287 | 0.095828055 |
| 0.273278283 | 2.540860827 | 0.011057993 | 0.095883102 |
| 0.124090106 | 2.540675218 | 0.011063864 | 0.095913558 |
| 0.389116694 | -2.540475738 | 0.011070177 | 0.095940971 |
| 0.137196072 | 2.540311726 | 0.011075371 | 0.095940971 |
| 0.736018934 | 2.540276102 | 0.011076499 | 0.095940971 |
| 0.166635918 | -2.540259906 | 0.011077012 | 0.095940971 |
| 0.270367611 | 2.540202673 | 0.011078825 | 0.095940971 |
| 0.130495092 | 2.539942472 | 0.01108707 | 0.095974564 |
| 0.318716273 | 2.539931285 | 0.011087425 | 0.095974564 |
| 0.409125758 | -2.539850109 | 0.011089999 | 0.095976408 |
| 1.296471176 | 2.539727927 | 0.011093873 | 0.095989508 |
| 0.349682061 | -2.539609483 | 0.011097631 | 0.096001588 |
| 0.272131897 | 2.539273342 | 0.0111083 | 0.096068962 |
| 0.210148095 | -2.539215247 | 0.011110145 | 0.096068962 |
| 0.363604773 | -2.538709573 | 0.011126214 | 0.09617155 |
| 0.121706355 | -2.538671362 | 0.011127429 | 0.09617155 |
| 0.458276655 | -2.538591501 | 0.011129969 | 0.09617155 |
| 0.148648499 | 2.538502879 | 0.011132789 | 0.09617155 |
| 0.270031595 | -2.538388455 | 0.01113643 | 0.09617155 |
| 0.312681522 | -2.538351312 | 0.011137612 | 0.09617155 |
| 0.079784229 | 2.538321325 | 0.011138566 | 0.09617155 |
| 0.274552411 | 2.537811041 | 0.011154819 | 0.096291433 |
| 0.127609613 | 2.537720375 | 0.011157709 | 0.096295935 |
| 0.173861129 | -2.537516608 | 0.011164207 | 0.096314782 |
| 0.51694696 | -2.537503318 | 0.011164631 | 0.096314782 |
| 0.180637222 | -2.53742618 | 0.011167092 | 0.096315573 |
| 0.186032509 | -2.53678991 | 0.011187407 | 0.096470327 |
| 0.505464306 | 2.53607718 | 0.011210202 | 0.096646398 |
| 3.38457518 | -2.535991569 | 0.011212943 | 0.096649534 |
| 2.726106196 | 2.535749969 | 0.011220682 | 0.096684837 |
| 0.632874136 | -2.535715216 | 0.011221795 | 0.096684837 |
| 0.261518678 | 2.53531097 | 0.011234754 | 0.096775984 |
| 1.036764017 | 2.534834716 | 0.011250039 | 0.096887121 |
| 0.07501457 | -2.534154903 | 0.011271889 | 0.097054737 |
| 3.384581756 | -2.533667585 | 0.011287575 | 0.097169222 |
| 0.308154666 | -2.533470663 | 0.011293919 | 0.097203254 |

| | | | |
|---|---|---|---|
| 0.167459619 | -2.53278011 | 0.011316192 | 0.097374332 |
| 0.422185614 | -2.531908217 | 0.011344368 | 0.097580106 |
| 0.106647079 | 2.531891615 | 0.011344905 | 0.097580106 |
| 0.130089005 | 2.531713736 | 0.011350662 | 0.097594211 |
| 0.14121895 | 2.531692594 | 0.011351346 | 0.097594211 |
| 0.218272668 | 2.531394373 | 0.011361003 | 0.097656588 |
| 0.069282117 | -2.531232781 | 0.011366239 | 0.097680942 |
| 0.119930381 | 2.530854871 | 0.011378492 | 0.097758884 |
| 0.067011689 | 2.530795724 | 0.011380411 | 0.097758884 |
| 0.349134759 | -2.530730667 | 0.011382521 | 0.097758884 |
| 0.32673767 | 2.53059231 | 0.011387012 | 0.097776795 |
| 0.584130874 | -2.530448658 | 0.011391676 | 0.097796188 |
| 0.221565369 | -2.529997539 | 0.011406333 | 0.097901345 |
| 0.082855393 | 2.529851079 | 0.011411095 | 0.097920256 |
| 3.384399477 | 2.529781659 | 0.011413353 | 0.097920256 |
| 0.424482543 | -2.529572662 | 0.011420152 | 0.097957924 |
| 0.114844883 | -2.529486894 | 0.011422944 | 0.097961202 |
| 0.115697877 | 2.529212807 | 0.011431869 | 0.098017066 |
| 0.124716196 | 2.528785482 | 0.011445796 | 0.098115786 |
| 0.195973129 | -2.528552982 | 0.01145338 | 0.098160101 |
| 0.911174451 | 2.527302202 | 0.011494255 | 0.09847494 |
| 0.979493831 | 2.527280679 | 0.01149496 | 0.09847494 |
| 0.185322499 | -2.526611046 | 0.011516897 | 0.098642092 |
| 0.330139266 | 2.526527324 | 0.011519643 | 0.098644826 |
| 0.35495602 | -2.526305109 | 0.011526932 | 0.098686464 |
| 0.130449188 | -2.525668978 | 0.011547823 | 0.098844504 |
| 0.069805556 | 2.525522174 | 0.011552649 | 0.098864998 |
| 0.23736459 | -2.525338855 | 0.011558678 | 0.098886862 |
| 0.3291356 | -2.525296586 | 0.011560068 | 0.098886862 |
| 3.384410563 | 2.525192995 | 0.011563477 | 0.098895211 |
| 0.071711735 | 2.524921357 | 0.011572418 | 0.098950869 |
| 3.384608383 | -2.524384562 | 0.011590106 | 0.099081275 |
| 0.300710759 | 2.523700803 | 0.011612672 | 0.099237353 |
| 0.326937611 | -2.523683439 | 0.011613245 | 0.099237353 |
| 0.255282371 | 2.523102306 | 0.011632455 | 0.09938062 |
| 0.620572419 | 2.522923045 | 0.011638387 | 0.099391435 |
| 0.145476503 | 2.522916285 | 0.01163861 | 0.099391435 |
| 0.094253398 | 2.522206617 | 0.011662119 | 0.099545652 |
| 1.284449067 | -2.522176118 | 0.01166313 | 0.099545652 |
| 0.24344807 | 2.522137701 | 0.011664404 | 0.099545652 |
| 0.285193475 | -2.521952135 | 0.011670559 | 0.099545652 |
| 0.201190838 | -2.521937799 | 0.011671034 | 0.099545652 |
| 0.155063235 | 2.521849612 | 0.011673961 | 0.099545652 |
| 0.192227098 | -2.52182775 | 0.011674686 | 0.099545652 |
| 0.104538311 | 2.521718041 | 0.011678327 | 0.099545652 |

| | | | |
|---|---|---|---|
| 0.362917148 | 2.521706689 | 0.011678704 | 0.099545652 |
| 0.205517358 | -2.521146873 | 0.011697302 | 0.099683272 |
| 2.708942344 | 2.520924186 | 0.011704707 | 0.099725475 |
| 0.192044309 | 2.520276713 | 0.011726261 | 0.099888188 |
| 0.116724235 | 2.520087858 | 0.011732555 | 0.099920863 |
| 0.427384441 | 2.519195797 | 0.011762323 | 0.100153408 |
| 0.11368835 | 2.518958298 | 0.01177026 | 0.100200003 |
| 3.384426441 | 2.518705634 | 0.011778708 | 0.100250936 |
| 0.247272925 | -2.518104374 | 0.011798835 | 0.100401222 |
| 0.098221798 | -2.518001389 | 0.011802286 | 0.100409568 |
| 0.11482649 | -2.517652295 | 0.011813988 | 0.100447196 |
| 0.396602143 | -2.517634771 | 0.011814576 | 0.100447196 |
| 0.309419293 | 2.517584667 | 0.011816257 | 0.100447196 |
| 0.150349893 | 2.517527429 | 0.011818177 | 0.100447196 |
| 0.36567139 | 2.517501069 | 0.011819061 | 0.100447196 |
| 0.167095491 | -2.516985027 | 0.011836386 | 0.100568985 |
| 0.26393379 | -2.516926913 | 0.011838338 | 0.100568985 |
| 0.154414925 | -2.516486019 | 0.01185316 | 0.100673865 |
| 3.38463303 | -2.51596787 | 0.0118706 | 0.100800934 |
| 0.503271877 | 2.515794635 | 0.011876436 | 0.100829431 |
| 0.167872208 | -2.515420619 | 0.011889045 | 0.100915403 |
| 0.357585333 | 2.514794484 | 0.011910179 | 0.101073691 |
| 0.078127977 | 2.514567064 | 0.011917863 | 0.101117798 |
| 3.384437176 | 2.514374512 | 0.011924373 | 0.101126981 |
| 0.354121655 | 2.514357594 | 0.011924945 | 0.101126981 |
| 0.386870989 | -2.514314354 | 0.011926407 | 0.101126981 |
| 0.217334602 | -2.513884793 | 0.011940943 | 0.101229124 |
| 0.522809827 | 2.513678783 | 0.01194792 | 0.101267154 |
| 0.37508129 | -2.513560036 | 0.011951943 | 0.10128014 |
| 3.38464103 | -2.513271 | 0.011961741 | 0.101342042 |
| 0.431903134 | 2.512712712 | 0.011980685 | 0.101472957 |
| 0.263483469 | 2.512622149 | 0.011983761 | 0.101472957 |
| 3.384441618 | 2.51259508 | 0.011984681 | 0.101472957 |
| 0.44238399 | -2.512148865 | 0.011999846 | 0.101580205 |
| 0.111500211 | 2.511477087 | 0.012022709 | 0.101752561 |
| 0.216162719 | -2.511241457 | 0.012030738 | 0.10177311 |
| 0.175053843 | -2.511229339 | 0.012031151 | 0.10177311 |
| 0.482541092 | -2.511185455 | 0.012032647 | 0.10177311 |
| 0.102131408 | 2.511051372 | 0.012037218 | 0.1017906 |
| 0.292715598 | -2.510936691 | 0.012041129 | 0.1018025 |
| 1.515897795 | 2.510852287 | 0.012044008 | 0.101805673 |
| 1.267538021 | 2.510720078 | 0.012048519 | 0.101811776 |
| 0.170423593 | 2.510624932 | 0.012051767 | 0.101811776 |
| 0.16540306 | 2.510608283 | 0.012052335 | 0.101811776 |
| 1.667557775 | 2.51053765 | 0.012054747 | 0.101811776 |

| | | | |
|---|---|---|---|
| 0.113865088 | 2.510206209 | 0.012066068 | 0.101886228 |
| 3.377832375 | 2.509776523 | 0.012080759 | 0.101970575 |
| 1.272614946 | -2.509767345 | 0.012081073 | 0.101970575 |
| 3.384449618 | 2.509409148 | 0.012093332 | 0.102052863 |
| 0.339062105 | 2.509249833 | 0.012098788 | 0.102077718 |
| 1.212291219 | 2.508929332 | 0.012109771 | 0.10214719 |
| 0.571178559 | -2.508862944 | 0.012112047 | 0.10214719 |
| 0.298189186 | -2.508266213 | 0.012132522 | 0.102298651 |
| 0.367099921 | -2.508038371 | 0.012140348 | 0.102343413 |
| 0.124234966 | -2.507870051 | 0.012146133 | 0.10237095 |
| 0.236741275 | -2.506721721 | 0.012185661 | 0.102682816 |
| 0.460156358 | 2.506518715 | 0.01219266 | 0.102712021 |
| 0.220196222 | 2.506474686 | 0.012194179 | 0.102712021 |
| 0.322928309 | 2.506391914 | 0.012197034 | 0.102714793 |
| 2.740510703 | 2.505740076 | 0.012219541 | 0.10279787 |
| 2.740510703 | 2.505740076 | 0.012219541 | 0.10279787 |
| 2.740510703 | 2.505740076 | 0.012219541 | 0.10279787 |
| 2.740510703 | 2.505740076 | 0.012219541 | 0.10279787 |
| 2.740510703 | 2.505740076 | 0.012219541 | 0.10279787 |
| 3.384664467 | -2.505466787 | 0.012228988 | 0.102856063 |
| 0.181346525 | 2.505148227 | 0.012240009 | 0.10292746 |
| 0.371379125 | -2.504654236 | 0.012257115 | 0.103049997 |
| 0.100059685 | 2.504335817 | 0.012268153 | 0.103121473 |
| 0.082187775 | 2.504066497 | 0.012277496 | 0.103158599 |
| 3.384463179 | 2.504062216 | 0.012277644 | 0.103158599 |
| 3.384669696 | -2.503744862 | 0.012288661 | 0.103220694 |
| 0.190168686 | -2.503703092 | 0.012290112 | 0.103220694 |
| 0.276840502 | -2.503208594 | 0.012307298 | 0.103343688 |
| 0.315198467 | 2.501590557 | 0.012363682 | 0.1037957 |
| 3.384677522 | -2.501180818 | 0.012377996 | 0.103890507 |
| 0.193308606 | 2.501121057 | 0.012380085 | 0.103890507 |
| 0.205615638 | 2.500976037 | 0.012385156 | 0.103911611 |
| 0.186864691 | 2.500745969 | 0.012393204 | 0.103954637 |
| 0.124315734 | -2.500683279 | 0.012395398 | 0.103954637 |
| 0.111153012 | 2.500555218 | 0.01239988 | 0.103970783 |
| 0.448003729 | -2.499953551 | 0.012420959 | 0.104126053 |
| 0.13412919 | 2.499797581 | 0.012426429 | 0.104149132 |
| 0.17548742 | -2.499728966 | 0.012428835 | 0.104149132 |
| 3.384684041 | -2.499056381 | 0.01245245 | 0.104325511 |
| 0.106639307 | 2.498844441 | 0.012459899 | 0.104329664 |
| 0.133089763 | 2.498817459 | 0.012460848 | 0.104329664 |
| 0.147162126 | 2.498651487 | 0.012466685 | 0.104329664 |
| 0.596168705 | -2.49858492 | 0.012469026 | 0.104329664 |
| 0.281151565 | 2.498538652 | 0.012470654 | 0.104329664 |
| 0.282538822 | 2.498502578 | 0.012471924 | 0.104329664 |

| | | | |
|---|---|---|---|
| 0.093245052 | 2.498478285 | 0.012472778 | 0.104329664 |
| 0.300875534 | -2.498458525 | 0.012473474 | 0.104329664 |
| 0.409914959 | -2.497383393 | 0.012511361 | 0.104625031 |
| 0.238644826 | 2.497278119 | 0.012515076 | 0.104625471 |
| 0.252175453 | 2.497236076 | 0.01251656 | 0.104625471 |
| 0.898245022 | -2.496773516 | 0.012532897 | 0.104740502 |
| 0.29378897 | -2.496665095 | 0.01253673 | 0.104750997 |
| 0.203086975 | 2.496248501 | 0.012551464 | 0.104852561 |
| 0.191491279 | 2.495741807 | 0.012569405 | 0.104980872 |
| 3.384484837 | 2.49565835 | 0.012572363 | 0.104984005 |
| 0.950041989 | -2.495467702 | 0.012579121 | 0.105018868 |
| 0.385931046 | 2.495303877 | 0.01258493 | 0.105045801 |
| 0.24379684 | -2.494875937 | 0.012600118 | 0.105101145 |
| 0.154133157 | -2.49483543 | 0.012601556 | 0.105101145 |
| 0.139986741 | 2.494797929 | 0.012602888 | 0.105101145 |
| 0.113290134 | 2.494773681 | 0.012603749 | 0.105101145 |
| 0.121897324 | 2.494752935 | 0.012604486 | 0.105101145 |
| 0.137951867 | 2.494648532 | 0.012608195 | 0.105110514 |
| 0.106704086 | 2.49442246 | 0.012616229 | 0.105138081 |
| 0.204512579 | 2.494409959 | 0.012616673 | 0.105138081 |
| 3.384488406 | 2.494289247 | 0.012620965 | 0.105140088 |
| 0.264829468 | -2.49425773 | 0.012622086 | 0.105140088 |
| 0.14732411 | -2.493966285 | 0.012632454 | 0.105193665 |
| 0.115309548 | 2.493922654 | 0.012634007 | 0.105193665 |
| 3.384489568 | 2.493844619 | 0.012636785 | 0.105193665 |
| 0.904884416 | 2.493786136 | 0.012638867 | 0.105193665 |
| 0.373326759 | 2.493517826 | 0.012648423 | 0.105251657 |
| 0.107762079 | 2.493425154 | 0.012651725 | 0.105255958 |
| 1.227820158 | 2.493358029 | 0.012654118 | 0.105255958 |
| 0.170876551 | 2.493270732 | 0.01265723 | 0.105260307 |
| 0.79691438 | 2.492947179 | 0.012668769 | 0.105334727 |
| 0.498090339 | -2.492851029 | 0.0126722 | 0.105341712 |
| 0.463297575 | 2.492575977 | 0.012682019 | 0.105401788 |
| 0.170475296 | 2.492315311 | 0.012691331 | 0.105457624 |
| 3.384706045 | -2.491962848 | 0.012703932 | 0.105540762 |
| 0.153108815 | 2.491769821 | 0.012710838 | 0.105576559 |
| 0.212878675 | 2.491660161 | 0.012714763 | 0.105587587 |
| 0.16487011 | -2.490909483 | 0.012741658 | 0.105789323 |
| 3.384498183 | 2.49056113 | 0.012754155 | 0.105871467 |
| 3.384499422 | 2.490090907 | 0.012771042 | 0.105990007 |
| 0.235709559 | -2.489973251 | 0.012775271 | 0.106003463 |
| 0.078465633 | 2.489625335 | 0.012787782 | 0.106085625 |
| 0.26646429 | -2.489283677 | 0.012800079 | 0.106145344 |
| 0.215969347 | 2.489261569 | 0.012800875 | 0.106145344 |
| 0.179302196 | -2.489175772 | 0.012803965 | 0.106145344 |

| | | | |
|---|---|---|---|
| 3.384714918 | -2.489135263 | 0.012805424 | 0.106145344 |
| 0.203237058 | -2.488722982 | 0.012820281 | 0.106224629 |
| 0.194711731 | -2.488703444 | 0.012820986 | 0.106224629 |
| 0.240089409 | -2.488652406 | 0.012822826 | 0.106224629 |
| 0.126472075 | 2.488529869 | 0.012827246 | 0.106239596 |
| 0.173373306 | -2.487973021 | 0.012847348 | 0.106384413 |
| 3.384505558 | 2.487769911 | 0.012854687 | 0.106396652 |
| 0.14136449 | 2.487722867 | 0.012856387 | 0.106396652 |
| 0.151503619 | 2.487714867 | 0.012856676 | 0.106396652 |
| 0.133859509 | 2.487547345 | 0.012862733 | 0.106425113 |
| 0.384373593 | -2.487261175 | 0.012873085 | 0.106489096 |
| 0.426344403 | -2.487029108 | 0.012881486 | 0.106536911 |
| 0.160537433 | -2.486877773 | 0.012886967 | 0.106560563 |
| 3.384510334 | 2.485972349 | 0.0129198 | 0.106810338 |
| 0.10375258 | 2.485466637 | 0.012938171 | 0.106927732 |
| 0.08718777 | 2.485436686 | 0.01293926 | 0.106927732 |
| 0.125051987 | -2.483987057 | 0.012992053 | 0.107342185 |
| 0.432590279 | -2.483627562 | 0.013005175 | 0.107428767 |
| 0.665161547 | -2.482971123 | 0.013029165 | 0.107584707 |
| 3.384734482 | -2.482966209 | 0.013029345 | 0.107584707 |
| 0.431912368 | 2.482851201 | 0.013033552 | 0.107597594 |
| 0.983167371 | -2.482759999 | 0.013036889 | 0.107603295 |
| 0.556012863 | 2.482551149 | 0.013044534 | 0.107644542 |
| 0.999205723 | -2.482175774 | 0.013058284 | 0.107723178 |
| 0.117125211 | -2.482146366 | 0.013059362 | 0.107723178 |
| 0.393003678 | 2.481637215 | 0.013078035 | 0.107855322 |
| 0.10897697 | -2.480990818 | 0.013101775 | 0.108029195 |
| 0.085916997 | -2.479993354 | 0.013138483 | 0.108309904 |
| 0.155446747 | -2.479503566 | 0.013156541 | 0.108436786 |
| 0.219959566 | 2.479189358 | 0.013168138 | 0.10850098 |
| 0.206564098 | 2.479147931 | 0.013169667 | 0.10850098 |
| 3.384528993 | 2.479020434 | 0.013174376 | 0.108517782 |
| 0.366312697 | 2.478838382 | 0.013181102 | 0.108542647 |
| 0.143029302 | 2.478794216 | 0.013182734 | 0.108542647 |
| 0.073471036 | 2.478514532 | 0.013193074 | 0.108590732 |
| 0.550935507 | 2.47849177 | 0.013193915 | 0.108590732 |
| 3.384532456 | 2.477742516 | 0.013221652 | 0.108786623 |
| 0.232221983 | -2.477704311 | 0.013223068 | 0.108786623 |
| 0.063729734 | 2.47729941 | 0.01323808 | 0.108888094 |
| 0.218501589 | 2.477188438 | 0.013242197 | 0.108899926 |
| 0.241668049 | -2.476862389 | 0.013254299 | 0.108964658 |
| 0.161747243 | -2.476831993 | 0.013255428 | 0.108964658 |
| 0.388818006 | -2.476615231 | 0.01326348 | 0.109008809 |
| 3.38453661 | 2.476214607 | 0.013278374 | 0.109109158 |
| 0.691212302 | 2.475521767 | 0.013304165 | 0.109298999 |

| | | | |
|---|---|---|---|
| 1.403092487 | 2.475221904 | 0.013315342 | 0.109368718 |
| 0.18171777 | 2.475135111 | 0.013318578 | 0.109373206 |
| 0.09294978 | -2.474664546 | 0.013336137 | 0.109495288 |
| 0.142610117 | 2.474388383 | 0.013346452 | 0.109555976 |
| 0.137965441 | -2.474214632 | 0.013352945 | 0.109555976 |
| 0.12100086 | 2.474209144 | 0.01335315 | 0.109555976 |
| 3.384762843 | -2.474178192 | 0.013354307 | 0.109555976 |
| 3.384763353 | -2.474021693 | 0.013360158 | 0.109581868 |
| 0.148932785 | -2.473941989 | 0.013363139 | 0.109584211 |
| 0.129376472 | -2.473592569 | 0.013376215 | 0.109669315 |
| 1.599512961 | -2.473217103 | 0.013390277 | 0.109762477 |
| 0.445516815 | -2.472905242 | 0.013401967 | 0.109836159 |
| 3.384548106 | 2.472014393 | 0.013435411 | 0.110088055 |
| 3.384549003 | 2.471688318 | 0.01344767 | 0.110166307 |
| 0.105433558 | -2.471568716 | 0.01345217 | 0.110178673 |
| 0.668785593 | 2.471504132 | 0.0134546 | 0.110178673 |
| 0.200867408 | -2.471318525 | 0.013461586 | 0.110213683 |
| 0.394232913 | -2.471081914 | 0.013470496 | 0.11026443 |
| 0.18960213 | 2.470438308 | 0.013494759 | 0.110421354 |
| 0.187274636 | -2.470429322 | 0.013495098 | 0.110421354 |
| 3.384552801 | 2.47031083 | 0.01349957 | 0.110427908 |
| 3.384775663 | -2.470264153 | 0.013501331 | 0.110427908 |
| 0.170957167 | 2.469665398 | 0.013523948 | 0.110568623 |
| 0.250957699 | 2.469664702 | 0.013523975 | 0.110568623 |
| 0.259556922 | -2.468690518 | 0.013560844 | 0.110832918 |
| 3.384781105 | -2.468613484 | 0.013563764 | 0.110832918 |
| 0.130870237 | 2.468594599 | 0.013564479 | 0.110832918 |
| 0.535109688 | -2.468192019 | 0.013579745 | 0.110935359 |
| 0.107875698 | -2.468003359 | 0.013586904 | 0.110971547 |
| 0.073339282 | 2.467405648 | 0.013609608 | 0.111132509 |
| 0.543635065 | -2.467256893 | 0.013615264 | 0.111132509 |
| 0.362203605 | -2.467216015 | 0.013616818 | 0.111132509 |
| 0.301418883 | 2.467196901 | 0.013617545 | 0.111132509 |
| 0.85196893 | 2.466831423 | 0.013631452 | 0.111223672 |
| 0.225240224 | -2.466689143 | 0.013636869 | 0.111245547 |
| 3.384787859 | -2.46657352 | 0.013641272 | 0.111259146 |
| 0.084700089 | -2.466195998 | 0.013655659 | 0.111354148 |
| 3.384789359 | -2.466121708 | 0.013658492 | 0.111354913 |
| 0.219451324 | -2.465811709 | 0.013670317 | 0.111428983 |
| 1.334232093 | 2.465326546 | 0.013688843 | 0.111557626 |
| 0.370817604 | 2.464937665 | 0.013703709 | 0.111635621 |
| 0.292053212 | -2.464932529 | 0.013703905 | 0.111635621 |
| 0.60140134 | -2.464331134 | 0.013726923 | 0.111800728 |
| 0.123284772 | -2.463376129 | 0.013763544 | 0.112076546 |
| 0.215262412 | -2.462901131 | 0.013781791 | 0.112189882 |

| | | | |
|---|---|---|---|
| 1.689685759 | -2.46287017 | 0.013782981 | 0.112189882 |
| 0.476561957 | 2.462790034 | 0.013786062 | 0.112192332 |
| 0.132798653 | 2.462718799 | 0.013788801 | 0.112192332 |
| 0.16248195 | -2.462323678 | 0.013804003 | 0.112277073 |
| 0.134596783 | 2.462304546 | 0.013804739 | 0.112277073 |
| 0.202352626 | 2.461907802 | 0.013820019 | 0.112378865 |
| 3.384803976 | -2.461744748 | 0.013826303 | 0.112407482 |
| 0.47457038 | 2.461535753 | 0.013834361 | 0.112450508 |
| 0.12816057 | -2.46140262 | 0.013839496 | 0.112469765 |
| 1.038022405 | -2.461204804 | 0.01384713 | 0.112509311 |
| 0.511618645 | -2.460641465 | 0.013868888 | 0.1126503 |
| 0.116765397 | -2.460598986 | 0.01387053 | 0.1126503 |
| 0.095233677 | 2.460540436 | 0.013872794 | 0.1126503 |
| 0.083872201 | 2.460137345 | 0.013888385 | 0.112730459 |
| 0.242721092 | 2.460054963 | 0.013891574 | 0.112730459 |
| 0.221467824 | -2.460028056 | 0.013892615 | 0.112730459 |
| 0.349355612 | -2.459998594 | 0.013893756 | 0.112730459 |
| 0.395857918 | 2.459579615 | 0.013909984 | 0.11283848 |
| 0.100755811 | -2.459511605 | 0.01391262 | 0.11283848 |
| 0.216115683 | -2.459165294 | 0.013926048 | 0.112924865 |
| 0.139858504 | 2.458840323 | 0.01393866 | 0.112994144 |
| 0.090248595 | 2.458801933 | 0.01394015 | 0.112994144 |
| 3.384585919 | 2.458482947 | 0.01395254 | 0.113072032 |
| 0.083736817 | 2.458124999 | 0.013966455 | 0.113162244 |
| 3.384817489 | -2.45773747 | 0.013981534 | 0.113261847 |
| 0.302812838 | -2.457659297 | 0.013984577 | 0.113263934 |
| 3.384818108 | -2.457554908 | 0.013988642 | 0.113274293 |
| 0.064985056 | -2.457334801 | 0.013997217 | 0.113301896 |
| 0.105981271 | 2.457270523 | 0.013999722 | 0.113301896 |
| 0.104027607 | 2.457199119 | 0.014002505 | 0.113301896 |
| 0.17389611 | 2.457181342 | 0.014003198 | 0.113301896 |
| 0.24595176 | -2.45694491 | 0.014012417 | 0.113329936 |
| 0.218503871 | -2.456911666 | 0.014013714 | 0.113329936 |
| 0.103310414 | -2.45687804 | 0.014015026 | 0.113329936 |
| 0.20316603 | -2.456312662 | 0.014037097 | 0.113485839 |
| 0.189004451 | 2.455614661 | 0.014064388 | 0.113666454 |
| 0.326096691 | 2.455598287 | 0.014065028 | 0.113666454 |
| 0.175300133 | -2.454928107 | 0.014091277 | 0.113855947 |
| 0.170881665 | -2.454349775 | 0.014113962 | 0.114016586 |
| 0.077303927 | 2.454063969 | 0.014125185 | 0.114084581 |
| 0.244650801 | -2.453876872 | 0.014132536 | 0.114121283 |
| 0.310186506 | -2.453622519 | 0.014142535 | 0.11414776 |
| 0.38194504 | -2.453617365 | 0.014142738 | 0.11414776 |
| 0.614044327 | -2.453579229 | 0.014144238 | 0.11414776 |
| 0.067842679 | -2.453004521 | 0.014166856 | 0.114240382 |

| | | | |
| --- | --- | --- | --- |
| 3.384601694 | 2.452961781 | 0.014168539 | 0.114240382 |
| 1.011870535 | 2.452884039 | 0.014171602 | 0.114240382 |
| 1.011870535 | 2.452884039 | 0.014171602 | 0.114240382 |
| 1.011870535 | 2.452884039 | 0.014171602 | 0.114240382 |
| 0.142794666 | -2.452859373 | 0.014172573 | 0.114240382 |
| 3.384834689 | -2.452690739 | 0.014179218 | 0.114271291 |
| 3.384836159 | -2.452262078 | 0.014196122 | 0.114369174 |
| 0.132105601 | 2.45224009 | 0.01419699 | 0.114369174 |
| 3.384604123 | 2.452117972 | 0.014201809 | 0.11436975 |
| 0.754897086 | 2.452095722 | 0.014202687 | 0.11436975 |
| 3.384605692 | 2.451573895 | 0.014223298 | 0.114491508 |
| 0.08488327 | -2.451570311 | 0.01422344 | 0.114491508 |
| 0.139401515 | 2.45095619 | 0.014247729 | 0.114664327 |
| 3.384841235 | -2.450785452 | 0.014254489 | 0.114696024 |
| 0.222779615 | -2.450661012 | 0.014259417 | 0.114712977 |
| 0.161214822 | -2.449839557 | 0.014291988 | 0.114951393 |
| 3.384844733 | -2.449771034 | 0.014294708 | 0.114951393 |
| 0.315087438 | -2.449059593 | 0.014322975 | 0.115153862 |
| 0.625850913 | 2.448885562 | 0.014329897 | 0.115153862 |
| 1.023385496 | -2.448816742 | 0.014332635 | 0.115153862 |
| 1.023385496 | -2.448816742 | 0.014332635 | 0.115153862 |
| 0.110516029 | -2.448781248 | 0.014334047 | 0.115153862 |
| 3.384848608 | -2.448649837 | 0.014339277 | 0.115173122 |
| 0.334956391 | -2.44836012 | 0.014350814 | 0.115243018 |
| 0.220357393 | -2.44805663 | 0.014362908 | 0.115307043 |
| 3.384615995 | 2.448017724 | 0.014364459 | 0.115307043 |
| 2.216847948 | -2.447642378 | 0.01437943 | 0.115404435 |
| 0.08425325 | 2.447047172 | 0.014403199 | 0.11557238 |
| 0.223867834 | -2.446737237 | 0.014415589 | 0.115615748 |
| 3.384855376 | -2.446698608 | 0.014417134 | 0.115615748 |
| 3.384855376 | -2.446698608 | 0.014417134 | 0.115615748 |
| 0.27711943 | -2.446268808 | 0.014434334 | 0.11573085 |
| 0.413490462 | -2.446123609 | 0.014440148 | 0.115754644 |
| 0.262031393 | -2.445992384 | 0.014445405 | 0.115773957 |
| 0.291963767 | -2.445893371 | 0.014449373 | 0.115782932 |
| 0.226259184 | 2.44576851 | 0.014454377 | 0.115800212 |
| 3.384624649 | 2.44505315 | 0.01448308 | 0.1160073 |
| 3.384861507 | -2.444938682 | 0.014487677 | 0.116021268 |
| 3.384861876 | -2.444833158 | 0.014491916 | 0.116025722 |
| 0.156041459 | 2.44478278 | 0.014493941 | 0.116025722 |
| 0.173607585 | 2.444566485 | 0.014502635 | 0.116072466 |
| 0.130776253 | -2.444271574 | 0.014514496 | 0.116144536 |
| 1.296482383 | 2.44417432 | 0.01451841 | 0.116152991 |
| 0.380159765 | -2.444043095 | 0.014523692 | 0.116172389 |
| 0.562809188 | 2.44373257 | 0.014536197 | 0.116249549 |

| | | | |
|---|---|---|---|
| 0.422502685 | 2.443472565 | 0.014546676 | 0.116303204 |
| 0.10610499 | -2.443384932 | 0.014550209 | 0.116303204 |
| 0.130863615 | -2.443353208 | 0.014551488 | 0.116303204 |
| 3.384630701 | 2.442992197 | 0.014566052 | 0.116396728 |
| 0.39074724 | 2.442851055 | 0.01457175 | 0.116403094 |
| 0.133984888 | 2.442830621 | 0.014572575 | 0.116403094 |
| 1.73242642 | -2.441929573 | 0.014608996 | 0.1166711 |
| 3.384874517 | -2.441227895 | 0.014637414 | 0.116855934 |
| 0.19366577 | -2.4412162 | 0.014637889 | 0.116855934 |
| 0.24513279 | 2.440708735 | 0.014658472 | 0.116988094 |
| 3.384876496 | -2.440666205 | 0.014660198 | 0.116988094 |
| 0.604132378 | 2.440415453 | 0.01467038 | 0.117046368 |
| 0.101109295 | -2.440190507 | 0.014679518 | 0.117081481 |
| 3.384639049 | 2.440165369 | 0.01468054 | 0.117081481 |
| 0.150385418 | -2.439888337 | 0.014691802 | 0.117148323 |
| 0.131005744 | -2.439679012 | 0.014700317 | 0.117193236 |
| 0.277710837 | 2.439536374 | 0.014706122 | 0.117198685 |
| 2.80562125 | 2.439520555 | 0.014706766 | 0.117198685 |
| 0.234940023 | -2.438854081 | 0.014733916 | 0.117392038 |
| 0.179690191 | -2.438732622 | 0.014738869 | 0.117408491 |
| 0.115118229 | 2.438513104 | 0.014747824 | 0.117438051 |
| 0.156927934 | -2.438500048 | 0.014748357 | 0.117438051 |
| 0.94882043 | 2.438067878 | 0.014766001 | 0.117555526 |
| 0.21849039 | 2.437892406 | 0.01477317 | 0.117569637 |
| 0.238091667 | -2.437882948 | 0.014773557 | 0.117569637 |
| 3.384887497 | -2.437557482 | 0.014786863 | 0.117652501 |
| 0.111702921 | 2.437370607 | 0.014794508 | 0.117690296 |
| 3.384647681 | 2.437262078 | 0.014798949 | 0.117702598 |
| 0.06317892 | 2.437122004 | 0.014804683 | 0.117725175 |
| 3.384649261 | 2.436732602 | 0.014820634 | 0.117828969 |
| 1.163829618 | -2.436632781 | 0.014824726 | 0.117838455 |
| 0.21460827 | 2.436468221 | 0.014831473 | 0.117869041 |
| 0.395331456 | 2.435631951 | 0.014865802 | 0.118118773 |
| 0.39838188 | 2.43521853 | 0.014882798 | 0.118215955 |
| 0.296151623 | 2.435193026 | 0.014883848 | 0.118215955 |
| 0.108830609 | 2.434912996 | 0.014895371 | 0.118284372 |
| 0.27940868 | -2.434807965 | 0.014899695 | 0.118295605 |
| 0.157212982 | 2.434647287 | 0.014906312 | 0.118314261 |
| 0.156488481 | 2.434609593 | 0.014907865 | 0.118314261 |
| 0.19262118 | 2.434322472 | 0.014919697 | 0.118385055 |
| 0.155092429 | 2.434076361 | 0.014929845 | 0.118429787 |
| 0.199048205 | -2.434044492 | 0.01493116 | 0.118429787 |
| 3.384657822 | 2.433875995 | 0.014938112 | 0.118461819 |
| 0.277446552 | 2.433570649 | 0.014950717 | 0.118513636 |
| 3.384901945 | -2.433508745 | 0.014953274 | 0.118513636 |

| | | | |
|---|---|---|---|
| 0.161240515 | -2.433426106 | 0.014956688 | 0.118513636 |
| 0.115556481 | 2.433365682 | 0.014959184 | 0.118513636 |
| 0.166165243 | -2.433364813 | 0.01495922 | 0.118513636 |
| 1.08755161 | 2.433003576 | 0.014974153 | 0.118608828 |
| 0.428585415 | -2.43250064 | 0.014994965 | 0.118750543 |
| 0.413834756 | 2.432178035 | 0.015008328 | 0.118833224 |
| 0.719069629 | 2.431929852 | 0.015018616 | 0.118891526 |
| 0.454588025 | -2.431066654 | 0.015054445 | 0.11915196 |
| 0.507221501 | -2.430849768 | 0.015063459 | 0.11919008 |
| 0.086803909 | -2.430809713 | 0.015065124 | 0.11919008 |
| 1.35353441 | 2.430420188 | 0.015081327 | 0.119295059 |
| 0.247201806 | -2.429372138 | 0.015124999 | 0.119617234 |
| 0.107914557 | 2.429280098 | 0.015128839 | 0.119624339 |
| 0.866406703 | -2.428813959 | 0.015148303 | 0.119754951 |
| 3.384673417 | 2.428720905 | 0.015152191 | 0.119762402 |
| 0.131830003 | 2.42849421 | 0.015161667 | 0.119814007 |
| 1.206540998 | 2.428415343 | 0.015164965 | 0.11981678 |
| 3.384674666 | 2.428310702 | 0.015169342 | 0.119828073 |
| 0.159370558 | -2.427772328 | 0.015191877 | 0.119948077 |
| 3.384922772 | -2.427738921 | 0.015193276 | 0.119948077 |
| 0.173466395 | 2.427736346 | 0.015193384 | 0.119948077 |
| 0.463354192 | -2.427576397 | 0.015200085 | 0.119977686 |
| 3.384923805 | -2.427454569 | 0.015205191 | 0.119994693 |
| 0.687835356 | -2.427234191 | 0.015214431 | 0.120044313 |
| 3.384926165 | -2.426806065 | 0.015232396 | 0.120162739 |
| 3.384679798 | 2.426629382 | 0.015239815 | 0.120197946 |
| 0.06949476 | -2.426544671 | 0.015243374 | 0.120202693 |
| 0.570466877 | -2.42640376 | 0.015249294 | 0.120226063 |
| 0.097313604 | 2.425897909 | 0.015270565 | 0.120370424 |
| 0.271518784 | 2.425748154 | 0.015276868 | 0.12038526 |
| 3.384930153 | -2.425712475 | 0.015278369 | 0.12038526 |
| 3.384682989 | 2.425587145 | 0.015283646 | 0.120403502 |
| 3.384683426 | 2.425444712 | 0.015289644 | 0.120405944 |
| 3.384931151 | -2.425439151 | 0.015289879 | 0.120405944 |
| 0.420747543 | -2.425326662 | 0.015294618 | 0.12040857 |
| 2.852149248 | 2.425290648 | 0.015296135 | 0.12040857 |
| 0.155046578 | -2.42519515 | 0.01530016 | 0.120416936 |
| 0.282719837 | -2.424825358 | 0.015315753 | 0.120516328 |
| 3.384935515 | -2.424246567 | 0.015340186 | 0.120682415 |
| 0.071987797 | 2.424184793 | 0.015342796 | 0.120682415 |
| 0.496330647 | -2.423819988 | 0.015358216 | 0.12078034 |
| 0.428192237 | -2.423723234 | 0.015362308 | 0.120789157 |
| 3.384937972 | -2.42357634 | 0.015368523 | 0.120814655 |
| 3.384938544 | -2.423420416 | 0.015375122 | 0.120823723 |
| 0.174943091 | 2.423408652 | 0.01537562 | 0.120823723 |

| | | | |
|---|---|---|---|
| 0.441629268 | -2.422528715 | 0.015412908 | 0.121093333 |
| 3.384942097 | -2.422453692 | 0.01541609 | 0.121094939 |
| 3.384693118 | 2.422295781 | 0.015422792 | 0.121124177 |
| 0.291870239 | 2.422056838 | 0.015432937 | 0.12116744 |
| 3.384943714 | -2.422014406 | 0.015434739 | 0.12116744 |
| 3.384943931 | -2.421955498 | 0.015437241 | 0.12116744 |
| 1.250365572 | -2.421771502 | 0.015445059 | 0.121205404 |
| 0.118307312 | 2.421117512 | 0.015472875 | 0.121400257 |
| 3.384696995 | 2.421042796 | 0.015476055 | 0.121401785 |
| 0.170128144 | -2.420634615 | 0.015493442 | 0.121506663 |
| 3.384698403 | 2.420588621 | 0.015495402 | 0.121506663 |
| 0.192992368 | -2.420454828 | 0.015501105 | 0.121523774 |
| 3.384698997 | 2.420397209 | 0.015503562 | 0.121523774 |
| 3.384950667 | -2.420130492 | 0.015514938 | 0.121589507 |
| 0.737161879 | 2.419918824 | 0.015523972 | 0.12162817 |
| 0.135652172 | 2.419874726 | 0.015525855 | 0.12162817 |
| 0.154450129 | -2.419457731 | 0.015543667 | 0.121744253 |
| 0.297384956 | -2.419331017 | 0.015549083 | 0.121763219 |
| 0.602172102 | 2.418599766 | 0.015580372 | 0.121977193 |
| 0.073665359 | -2.418552242 | 0.015582408 | 0.121977193 |
| 0.151581248 | 2.418369821 | 0.015590223 | 0.122014876 |
| 0.2725462 | 2.417892812 | 0.015610675 | 0.122151425 |
| 3.384961074 | -2.41732637 | 0.015634991 | 0.122303251 |
| 0.524724954 | 2.417300708 | 0.015636094 | 0.122303251 |
| 0.376346533 | 2.417144086 | 0.015642824 | 0.122332357 |
| 0.233158484 | -2.417042805 | 0.015647177 | 0.122342869 |
| 3.3847109 | 2.416578227 | 0.015667159 | 0.1224734 |
| 0.172974318 | -2.416514643 | 0.015669896 | 0.1224734 |
| 1.273048739 | -2.415862131 | 0.015698004 | 0.122669507 |
| 0.534525148 | -2.415587551 | 0.015709845 | 0.122738449 |
| 3.384967824 | -2.415517229 | 0.015712879 | 0.122738567 |
| 0.283453546 | -2.414997098 | 0.015735335 | 0.122890367 |
| 0.290594349 | -2.414582885 | 0.015753238 | 0.123006561 |
| 3.384972534 | -2.414259494 | 0.015767229 | 0.12307668 |
| 3.384972625 | -2.414235371 | 0.015768273 | 0.12307668 |
| 0.288803884 | 2.413874755 | 0.015783887 | 0.123165683 |
| 0.271002932 | -2.413799114 | 0.015787164 | 0.123165683 |
| 0.432048035 | 2.413762198 | 0.015788763 | 0.123165683 |
| 0.201974058 | -2.413448296 | 0.01580237 | 0.123217038 |
| 3.384975758 | -2.413400594 | 0.015804438 | 0.123217038 |
| 3.384975758 | -2.413400594 | 0.015804438 | 0.123217038 |
| 0.65595047 | 2.413328244 | 0.015807576 | 0.123217875 |
| 0.303916455 | -2.413133076 | 0.015816044 | 0.123260247 |
| 3.384977665 | -2.41289339 | 0.015826448 | 0.123317694 |
| 0.261287079 | -2.412618963 | 0.015838368 | 0.123363957 |

| | | | |
|---|---|---|---|
| 1.37353488 | -2.412616984 | 0.015838454 | 0.123363957 |
| 0.180773338 | -2.412284681 | 0.015852898 | 0.123452812 |
| 0.469264638 | 2.412111155 | 0.015860445 | 0.123487933 |
| 3.384981349 | -2.41191549 | 0.015868959 | 0.123525442 |
| 0.215326463 | -2.411839336 | 0.015872274 | 0.123525442 |
| 0.156536495 | -2.411791022 | 0.015874377 | 0.123525442 |
| 1.299700991 | -2.411557823 | 0.015884533 | 0.123580815 |
| 0.164563675 | 2.410296246 | 0.015939572 | 0.12398529 |
| 0.25024427 | -2.410193086 | 0.01594408 | 0.123996633 |
| 0.287468299 | 2.409857556 | 0.01595875 | 0.124063543 |
| 3.38498913 | -2.409856726 | 0.015958786 | 0.124063543 |
| 0.290036835 | -2.409727909 | 0.015964422 | 0.124063908 |
| 0.183834181 | 2.40971615 | 0.015964936 | 0.124063908 |
| 1.000729596 | 2.409518341 | 0.015973593 | 0.124107462 |
| 3.384991986 | -2.409103792 | 0.015991749 | 0.124142727 |
| 0.684295409 | -2.409098274 | 0.015991991 | 0.124142727 |
| 0.214398094 | 2.409096993 | 0.015992047 | 0.124142727 |
| 1.560970206 | 2.40907453 | 0.015993032 | 0.124142727 |
| 0.293178041 | 2.409066152 | 0.015993399 | 0.124142727 |
| 0.287890014 | -2.408942619 | 0.015998813 | 0.124161051 |
| 1.000862463 | -2.408457304 | 0.0160201 | 0.124302524 |
| 0.666596916 | -2.408314186 | 0.016026382 | 0.124327542 |
| 0.076995481 | 2.407653094 | 0.016055429 | 0.124529117 |
| 0.081943822 | 2.407118706 | 0.016078943 | 0.124687707 |
| 0.44461151 | -2.406216483 | 0.01611871 | 0.124963976 |
| 3.385003155 | -2.406171031 | 0.016120716 | 0.124963976 |
| 0.141439691 | 2.405919705 | 0.01613181 | 0.125026139 |
| 0.142697088 | 2.405585776 | 0.016146561 | 0.125116614 |
| 0.204501466 | -2.405114085 | 0.016167418 | 0.125238347 |
| 3.384747352 | 2.405091175 | 0.016168431 | 0.125238347 |
| 3.384748037 | 2.404878366 | 0.016177849 | 0.125266712 |
| 3.385008138 | -2.404869196 | 0.016178255 | 0.125266712 |
| 0.130126091 | 2.404750265 | 0.016183521 | 0.125283624 |
| 3.385010137 | -2.404348142 | 0.016201336 | 0.125372928 |
| 0.211001784 | -2.404345451 | 0.016201455 | 0.125372928 |
| 0.09113174 | 2.404281103 | 0.016204308 | 0.125372928 |
| 0.282796226 | 2.403669778 | 0.016231428 | 0.125558866 |
| 0.088190452 | -2.40355346 | 0.016236593 | 0.125574927 |
| 3.385013785 | -2.403398496 | 0.016243476 | 0.125604267 |
| 3.385014211 | -2.403287931 | 0.016248388 | 0.125618363 |
| 0.082137838 | 2.402727969 | 0.016273288 | 0.125786947 |
| 0.055251499 | 2.402314504 | 0.016291695 | 0.12590529 |
| 0.188333859 | 2.40196164 | 0.016307418 | 0.126002854 |
| 3.384758281 | 2.401706441 | 0.016318798 | 0.126066825 |
| 0.331430306 | 2.401226852 | 0.016340203 | 0.126208203 |

| | | | |
|---|---|---|---|
| 0.300132557 | 2.400582986 | 0.016368979 | 0.126406446 |
| 0.28631945 | 2.400478759 | 0.016373641 | 0.126418438 |
| 0.149046845 | -2.400160151 | 0.0163879 | 0.12648586 |
| 0.278306084 | -2.400144625 | 0.016388595 | 0.12648586 |
| 0.080469218 | -2.399829979 | 0.016402688 | 0.126570603 |
| 0.345581763 | -2.399202008 | 0.016430847 | 0.126755323 |
| 0.108598368 | -2.399157115 | 0.016432862 | 0.126755323 |
| 0.338607193 | -2.39867488 | 0.016454517 | 0.126898285 |
| 0.263715657 | 2.398522684 | 0.016461357 | 0.126909666 |
| 0.09118604 | -2.398433755 | 0.016465354 | 0.126909666 |
| 0.104914472 | 2.398433697 | 0.016465357 | 0.126909666 |
| 0.374065422 | -2.397975723 | 0.016485958 | 0.127013792 |
| 1.667771815 | 2.397944858 | 0.016487347 | 0.127013792 |
| 0.135284892 | 2.397925057 | 0.016488238 | 0.127013792 |
| 0.155747137 | -2.397692605 | 0.016498704 | 0.12707034 |
| 3.385037155 | -2.397365515 | 0.016513442 | 0.12715322 |
| 0.115154805 | 2.397314965 | 0.01651572 | 0.12715322 |
| 3.385037655 | -2.397237465 | 0.016519214 | 0.127156041 |
| 0.655869048 | -2.39711443 | 0.016524762 | 0.12717467 |
| 0.175608412 | 2.396975706 | 0.01653102 | 0.127198751 |
| 0.323862983 | -2.396831229 | 0.016537539 | 0.127216986 |
| 0.609418496 | -2.39678451 | 0.016539648 | 0.127216986 |
| 0.128583733 | 2.396362761 | 0.016558693 | 0.127339388 |
| 0.875552183 | 2.39627613 | 0.016562608 | 0.127345405 |
| 3.384777482 | 2.395823553 | 0.016583071 | 0.127461276 |
| 0.105523681 | -2.395736958 | 0.016586989 | 0.127461276 |
| 0.35259484 | 2.39568101 | 0.016589521 | 0.127461276 |
| 3.385043885 | -2.395643769 | 0.016591206 | 0.127461276 |
| 0.156211304 | 2.39553867 | 0.016595964 | 0.127461276 |
| 0.224334239 | -2.395527094 | 0.016596488 | 0.127461276 |
| 0.108786615 | 2.395280922 | 0.016607636 | 0.127495793 |
| 3.384779377 | 2.395247404 | 0.016609154 | 0.127495793 |
| 3.385045545 | -2.395220133 | 0.016610389 | 0.127495793 |
| 0.18238693 | 2.395097829 | 0.016615931 | 0.127514257 |
| 0.987693997 | -2.394577234 | 0.016639539 | 0.12760453 |
| 0.443053718 | -2.394569057 | 0.01663991 | 0.12760453 |
| 0.148732975 | -2.394562867 | 0.016640191 | 0.12760453 |
| 0.158726507 | 2.394561593 | 0.016640248 | 0.12760453 |
| 3.38478392 | 2.393869026 | 0.016671701 | 0.127821613 |
| 0.241409777 | -2.393640804 | 0.016682077 | 0.127877052 |
| 0.457640285 | -2.393490343 | 0.016688921 | 0.127905398 |
| 0.255620169 | 2.393346584 | 0.016695462 | 0.127931415 |
| 0.091420751 | 2.39310135 | 0.016706626 | 0.127992836 |
| 0.289834916 | -2.392810396 | 0.016719879 | 0.12807024 |
| 0.290657803 | -2.392206391 | 0.016747422 | 0.12825259 |

| | | | |
|---|---|---|---|
| 0.283417761 | 2.392150029 | 0.016749994 | 0.12825259 |
| 1.640092167 | 2.39194806 | 0.016759214 | 0.128299024 |
| 0.189462347 | -2.391851247 | 0.016763635 | 0.128308711 |
| 0.258034944 | 2.391173855 | 0.016794598 | 0.128518502 |
| 0.373764698 | 2.391113345 | 0.016797366 | 0.128518502 |
| 0.116631858 | 2.390749205 | 0.016814034 | 0.128621824 |
| 0.152452675 | 2.390512531 | 0.016824875 | 0.128669004 |
| 3.385064247 | -2.390476392 | 0.016826531 | 0.128669004 |
| 3.384795904 | 2.390254507 | 0.016836701 | 0.12869893 |
| 0.19660259 | -2.390252884 | 0.016836775 | 0.12869893 |
| 0.323161857 | -2.390092075 | 0.016844149 | 0.128719402 |
| 3.385065913 | -2.390056409 | 0.016845785 | 0.128719402 |
| 0.113840435 | -2.389880026 | 0.016853877 | 0.128757036 |
| 3.38479817 | 2.389574397 | 0.016867907 | 0.128840009 |
| 0.084084495 | 2.389112496 | 0.01688913 | 0.128977883 |
| 0.260780715 | -2.388800562 | 0.016903476 | 0.129063194 |
| 0.168693181 | 2.38851644 | 0.016916551 | 0.129138781 |
| 3.385072779 | -2.388329533 | 0.016925158 | 0.129180229 |
| 0.123139089 | -2.388129838 | 0.016934358 | 0.129226187 |
| 0.437523931 | 2.387760762 | 0.016951372 | 0.12929317 |
| 1.044687903 | 2.387736352 | 0.016952498 | 0.12929317 |
| 0.222331167 | 2.387708673 | 0.016953775 | 0.12929317 |
| 0.135974014 | 2.387663566 | 0.016955856 | 0.12929317 |
| 0.52355074 | 2.387326573 | 0.016971408 | 0.129387494 |
| 3.385077624 | -2.387115183 | 0.01698117 | 0.129423091 |
| 0.337832359 | -2.387084396 | 0.016982592 | 0.129423091 |
| 1.601633706 | 2.387018712 | 0.016985627 | 0.129423091 |
| 0.186496621 | 2.386871859 | 0.016992413 | 0.129450538 |
| 3.385079301 | -2.386695662 | 0.017000558 | 0.129464075 |
| 3.385079301 | -2.386695662 | 0.017000558 | 0.129464075 |
| 1.721602008 | -2.386574942 | 0.017006141 | 0.129482336 |
| 0.278666364 | -2.386149731 | 0.017025818 | 0.12960788 |
| 0.902062462 | 2.386043232 | 0.017030749 | 0.129621151 |
| 0.089485711 | -2.385238114 | 0.01706807 | 0.129880888 |
| 0.127117191 | -2.384960254 | 0.017080967 | 0.129954705 |
| 0.126826542 | -2.384650394 | 0.017095359 | 0.130039869 |
| 0.322575845 | -2.384537978 | 0.017100583 | 0.130055274 |
| 0.575496942 | 2.384454948 | 0.017104442 | 0.130060297 |
| 0.130496495 | -2.384259984 | 0.017113507 | 0.130104896 |
| 0.095621098 | 2.384188705 | 0.017116823 | 0.130105772 |
| 0.280978273 | -2.383924828 | 0.017129101 | 0.130174764 |
| 0.090740518 | 2.383019917 | 0.017171265 | 0.13047081 |
| 0.177068893 | -2.382944023 | 0.017174806 | 0.130473328 |
| 3.385096161 | -2.382500556 | 0.017195506 | 0.130582225 |
| 1.250566779 | 2.382499319 | 0.017195564 | 0.130582225 |

| | | | |
|---|---|---|---|
| 0.300797649 | -2.382234241 | 0.017207948 | 0.130651865 |
| 0.370072712 | -2.382070283 | 0.017215611 | 0.130685647 |
| 0.533750137 | 2.381606658 | 0.017237298 | 0.130825849 |
| 0.363175738 | -2.38136538 | 0.017248594 | 0.130887147 |
| 3.38510206 | -2.381042591 | 0.017263716 | 0.130977451 |
| 0.363808018 | 2.380767177 | 0.017276627 | 0.131050955 |
| 0.168235797 | -2.380680421 | 0.017280696 | 0.131057369 |
| 1.31823953 | 2.380139471 | 0.017306087 | 0.13118185 |
| 3.385105822 | -2.38011505 | 0.017307234 | 0.13118185 |
| 0.434338327 | -2.380064657 | 0.017309601 | 0.13118185 |
| 3.385106063 | -2.380055815 | 0.017310016 | 0.13118185 |
| 0.194894482 | 2.379831983 | 0.017320533 | 0.131237094 |
| 0.251214813 | -2.379582693 | 0.017332254 | 0.131301429 |
| 0.203569516 | -2.37901042 | 0.017359185 | 0.131480953 |
| 0.557350759 | 2.378902759 | 0.017364256 | 0.131494863 |
| 0.200150456 | 2.378531507 | 0.017381751 | 0.131568393 |
| 0.114712812 | -2.378482084 | 0.017384082 | 0.131568393 |
| 0.204376301 | 2.37838955 | 0.017388445 | 0.131568393 |
| 0.228302208 | -2.378361856 | 0.017389751 | 0.131568393 |
| 0.086884206 | 2.378321057 | 0.017391676 | 0.131568393 |
| 1.344768376 | 2.378284896 | 0.017393382 | 0.131568393 |
| 0.104943242 | 2.377750584 | 0.017418603 | 0.131734668 |
| 0.185246325 | 2.377276524 | 0.017441008 | 0.131878483 |
| 0.146373704 | 2.377210999 | 0.017444106 | 0.131878483 |
| 0.173262458 | 2.377093039 | 0.017449686 | 0.131890384 |
| 3.385118354 | -2.37704057 | 0.017452169 | 0.131890384 |
| 3.385120306 | -2.376563638 | 0.017474747 | 0.132036472 |
| 1.672210563 | 2.37647344 | 0.01747902 | 0.13204277 |
| 3.385121033 | -2.376386037 | 0.017483161 | 0.13204277 |
| 1.58285571 | -2.376324943 | 0.017486056 | 0.13204277 |
| 0.167577 | -2.376263061 | 0.017488989 | 0.13204277 |
| 0.322005318 | 2.376072969 | 0.017498002 | 0.13204277 |
| 3.384843912 | 2.376072902 | 0.017498005 | 0.13204277 |
| 0.371029143 | -2.376066397 | 0.017498314 | 0.13204277 |
| 0.098202211 | -2.375959548 | 0.017503382 | 0.132056502 |
| 0.202884034 | 2.375691217 | 0.017516114 | 0.132104861 |
| 3.384845245 | 2.375685682 | 0.017516377 | 0.132104861 |
| 0.178623779 | -2.375619072 | 0.017519539 | 0.132104861 |
| 0.18871082 | 2.374542806 | 0.017570699 | 0.132420831 |
| 0.11208193 | -2.374335511 | 0.017580567 | 0.132420831 |
| 3.38485 | 2.374307659 | 0.017581894 | 0.132420831 |
| 3.385129721 | -2.374270662 | 0.017583656 | 0.132420831 |
| 3.385130239 | -2.374144797 | 0.017589651 | 0.132420831 |
| 3.385130365 | -2.374114218 | 0.017591108 | 0.132420831 |
| 0.207684813 | -2.374060837 | 0.017593651 | 0.132420831 |

| | | | |
|---|---|---|---|
| 0.887474275 | 2.374053276 | 0.017594012 | 0.132420831 |
| 0.887474275 | 2.374053276 | 0.017594012 | 0.132420831 |
| 0.887474275 | 2.374053276 | 0.017594012 | 0.132420831 |
| 0.268964251 | -2.373370726 | 0.017626562 | 0.132641266 |
| 0.210587915 | 2.373053481 | 0.017641709 | 0.132714826 |
| 0.817311472 | -2.373029271 | 0.017642866 | 0.132714826 |
| 3.384855185 | 2.372809884 | 0.017653348 | 0.132769111 |
| 3.384855593 | 2.372692248 | 0.017658971 | 0.132786837 |
| 3.38513709 | -2.372484408 | 0.017668909 | 0.132837 |
| 3.384859818 | 2.371476053 | 0.017717195 | 0.133164089 |
| 0.400997421 | 2.371439107 | 0.017718966 | 0.133164089 |
| 0.170416319 | 2.371039181 | 0.017738151 | 0.133241582 |
| 0.114271487 | -2.370969699 | 0.017741486 | 0.133241582 |
| 1.51018995 | 2.370958769 | 0.01774201 | 0.133241582 |
| 3.385143696 | -2.37088974 | 0.017745324 | 0.133241582 |
| 0.329231107 | -2.37085248 | 0.017747113 | 0.133241582 |
| 0.43122959 | 2.370814424 | 0.01774894 | 0.133241582 |
| 0.464778652 | 2.370199951 | 0.017778468 | 0.133438608 |
| 3.385147019 | -2.370089601 | 0.017783775 | 0.133453806 |
| 3.385148463 | -2.369742522 | 0.017800477 | 0.133540242 |
| 3.384866105 | 2.369672383 | 0.017803853 | 0.133540242 |
| 1.732173098 | -2.369645524 | 0.017805147 | 0.133540242 |
| 0.168298634 | 2.369222123 | 0.017825544 | 0.133668569 |
| 0.13660094 | -2.368783012 | 0.01784672 | 0.133802685 |
| 0.104019165 | 2.368542732 | 0.017858317 | 0.133864945 |
| 0.16436218 | -2.368391739 | 0.017865608 | 0.133894912 |
| 0.536570362 | -2.368276329 | 0.017871183 | 0.133912006 |
| 0.160308357 | -2.368105732 | 0.017879425 | 0.133949085 |
| 0.118878631 | 2.368029302 | 0.01788312 | 0.133952077 |
| 0.169980179 | 2.367611895 | 0.017903305 | 0.134078576 |
| 0.141093594 | -2.367538423 | 0.017906861 | 0.134080504 |
| 0.869955576 | -2.367446249 | 0.017911322 | 0.134089212 |
| 0.182035779 | 2.367337469 | 0.017916588 | 0.134103943 |
| 0.166797002 | 2.367129302 | 0.017926669 | 0.134154701 |
| 0.139918224 | -2.366720947 | 0.017946459 | 0.134264624 |
| 0.195368738 | -2.366585548 | 0.017953025 | 0.134264624 |
| 1.65140533 | -2.366574108 | 0.017953579 | 0.134264624 |
| 0.275161347 | -2.366553762 | 0.017954566 | 0.134264624 |
| 0.215381725 | -2.366301152 | 0.017966823 | 0.134331572 |
| 2.38487362 | 2.366066245 | 0.017978227 | 0.134392124 |
| 0.115194151 | -2.365602906 | 0.01800074 | 0.134535677 |
| 0.26148874 | -2.365249866 | 0.01801791 | 0.134567435 |
| 3.384881658 | 2.365243331 | 0.018018228 | 0.134567435 |
| 3.384881658 | 2.365243331 | 0.018018228 | 0.134567435 |
| 3.384881658 | 2.365243331 | 0.018018228 | 0.134567435 |

| | | | |
|---|---|---|---|
| 0.242903557 | -2.364929642 | 0.018033497 | 0.134637502 |
| 0.464512652 | -2.364914522 | 0.018034233 | 0.134637502 |
| 0.124796138 | 2.364675099 | 0.018045895 | 0.134699831 |
| 2.217916937 | -2.36453015 | 0.018052958 | 0.134727819 |
| 1.626785374 | -2.36396414 | 0.018080563 | 0.134909069 |
| 3.384886539 | 2.363862809 | 0.018085508 | 0.134921212 |
| 0.34840174 | 2.363772847 | 0.0180899 | 0.134929219 |
| 0.654271355 | -2.363666793 | 0.018095079 | 0.134937372 |
| 0.472370576 | 2.363614543 | 0.018097631 | 0.134937372 |
| 3.385174861 | -2.363444483 | 0.018105939 | 0.134974565 |
| 0.089007709 | 2.363230821 | 0.018116382 | 0.135027656 |
| 0.172280653 | -2.362540537 | 0.018150156 | 0.135254592 |
| 0.151881757 | -2.362052151 | 0.018174085 | 0.135408093 |
| 2.872099126 | -2.361637073 | 0.018194444 | 0.135534943 |
| 0.345965661 | 2.361414101 | 0.018205389 | 0.13559163 |
| 3.384897391 | 2.360809259 | 0.018235107 | 0.135767456 |
| 0.188999144 | -2.360760868 | 0.018237486 | 0.135767456 |
| 0.411133392 | 2.360729797 | 0.018239014 | 0.135767456 |
| 0.107269707 | 2.360476632 | 0.018251468 | 0.1358206 |
| 0.173627252 | -2.360448859 | 0.018252835 | 0.1358206 |
| 0.519482401 | 2.360159163 | 0.018267096 | 0.135901844 |
| 0.36881909 | -2.360044675 | 0.018272734 | 0.135918923 |
| 0.386485939 | -2.359880498 | 0.018280823 | 0.135954215 |
| 3.384900999 | 2.359798636 | 0.018284857 | 0.135959349 |
| 0.180641816 | -2.359588197 | 0.018295231 | 0.136011614 |
| 3.38519234 | -2.359324887 | 0.018308219 | 0.136083287 |
| 0.133767482 | -2.358863067 | 0.018331018 | 0.136227847 |
| 0.975618549 | -2.358058204 | 0.018370812 | 0.136498627 |
| 0.154753708 | 2.357793757 | 0.018383904 | 0.136570939 |
| 0.100655156 | -2.357621865 | 0.018392417 | 0.136609226 |
| 0.109899376 | 2.35747923 | 0.018399485 | 0.136625362 |
| 3.384909546 | 2.357414674 | 0.018402684 | 0.136625362 |
| 3.385200673 | -2.357374588 | 0.018404671 | 0.136625362 |
| 0.208033026 | -2.357265693 | 0.018410069 | 0.136640489 |
| 0.117518127 | -2.357154013 | 0.018415607 | 0.136656646 |
| 3.385202571 | -2.356931789 | 0.018426631 | 0.136713499 |
| 0.36387102 | -2.356794437 | 0.018433448 | 0.136738473 |
| 0.124400059 | 2.356692175 | 0.018438524 | 0.136738473 |
| 0.422391876 | 2.356660707 | 0.018440087 | 0.136738473 |
| 3.385205362 | -2.356281103 | 0.018458943 | 0.13685334 |
| 0.200149439 | 2.356100041 | 0.018467943 | 0.136872936 |
| 0.052897611 | 2.356088933 | 0.018468496 | 0.136872936 |
| 0.20271872 | -2.356024774 | 0.018471686 | 0.136872936 |
| 0.097814161 | 2.355907491 | 0.018477519 | 0.136891208 |
| 0.106302301 | 2.355811125 | 0.018482312 | 0.136901778 |

| | | | |
|---|---|---|---|
| 0.104729829 | 2.355723532 | 0.018486671 | 0.136909118 |
| 3.384915945 | 2.355638096 | 0.018490923 | 0.136915668 |
| 0.527655923 | -2.3552361 | 0.01851094 | 0.137032563 |
| 0.114234258 | 2.355185714 | 0.018513451 | 0.137032563 |
| 0.081020044 | 2.355097369 | 0.018517853 | 0.1370402 |
| 0.357121287 | 2.354686619 | 0.018538332 | 0.137166792 |
| 0.784170285 | -2.354190076 | 0.018563116 | 0.137325178 |
| 3.385216585 | -2.35367527 | 0.018588842 | 0.137490476 |
| 3.385217555 | -2.353450622 | 0.018600078 | 0.137523545 |
| 3.385217555 | -2.353450622 | 0.018600078 | 0.137523545 |
| 0.189564434 | -2.352875501 | 0.01862887 | 0.137711382 |
| 0.149319185 | 2.352789622 | 0.018633173 | 0.137718149 |
| 1.946328835 | 2.352690277 | 0.018638151 | 0.137729908 |
| 0.120852537 | -2.352539641 | 0.018645702 | 0.137740307 |
| 3.384927437 | 2.352466466 | 0.018649371 | 0.137740307 |
| 0.299260794 | -2.352459475 | 0.018649722 | 0.137740307 |
| 3.385222699 | -2.352262185 | 0.018659617 | 0.137788362 |
| 0.261668244 | -2.352085467 | 0.018668485 | 0.137828811 |
| 0.191111969 | 2.351832476 | 0.018681186 | 0.137882039 |
| 0.115200062 | -2.351770568 | 0.018684295 | 0.137882039 |
| 0.505557145 | 2.351739256 | 0.018685868 | 0.137882039 |
| 0.218392998 | -2.351589833 | 0.018693375 | 0.137912402 |
| 0.681108082 | -2.351320076 | 0.018706934 | 0.137987397 |
| 0.329887015 | 2.3511409 | 0.018715945 | 0.138028823 |
| 0.13508413 | -2.350843724 | 0.018730899 | 0.138114052 |
| 0.123749264 | 2.350529926 | 0.0187467 | 0.1382055 |
| 3.385231041 | -2.350341706 | 0.018756184 | 0.138250346 |
| 0.424415095 | -2.350228564 | 0.018761886 | 0.138267314 |
| 0.197516541 | 2.350153379 | 0.018765677 | 0.138270184 |
| 0.48905391 | -2.350083806 | 0.018769185 | 0.138270974 |
| 3.385232705 | -2.349959676 | 0.018775445 | 0.138292037 |
| 0.12059798 | 2.349864555 | 0.018780244 | 0.138302326 |
| 0.425159895 | 2.349666381 | 0.018790244 | 0.138321889 |
| 0.21156469 | -2.349561441 | 0.018795542 | 0.138321889 |
| 0.29833141 | 2.349502986 | 0.018798493 | 0.138321889 |
| 0.240224423 | -2.349483801 | 0.018799462 | 0.138321889 |
| 0.255744546 | 2.349474922 | 0.01879991 | 0.138321889 |
| 1.588346574 | 2.349068418 | 0.018820448 | 0.138447944 |
| 0.10953522 | -2.348529448 | 0.018847709 | 0.138623398 |
| 1.336613141 | -2.348025888 | 0.018873209 | 0.138785848 |
| 0.262352421 | -2.347810751 | 0.018884113 | 0.138829749 |
| 3.385242256 | -2.347773369 | 0.018886009 | 0.138829749 |
| 0.656547658 | 2.347576998 | 0.018895967 | 0.138862437 |
| 3.38524323 | -2.347550994 | 0.018897286 | 0.138862437 |
| 0.153313602 | -2.347310756 | 0.018909476 | 0.138926904 |

| | | | |
| --- | --- | --- | --- |
| 0.179242042 | 2.347127472 | 0.018918781 | 0.138970153 |
| 0.24220046 | -2.346514967 | 0.018949905 | 0.139173635 |
| 0.464845408 | 2.346123576 | 0.018969817 | 0.139294711 |
| 3.385250674 | -2.345855644 | 0.018983458 | 0.139369708 |
| 0.178404971 | -2.345673669 | 0.018992728 | 0.139407674 |
| 0.9359138 | 2.345619524 | 0.018995487 | 0.139407674 |
| 0.259040416 | -2.345431959 | 0.019005047 | 0.139427308 |
| 3.384953261 | 2.345423625 | 0.019005472 | 0.139427308 |
| 3.385253553 | -2.34520174 | 0.019016787 | 0.139427308 |
| 3.385254201 | -2.345054622 | 0.019024292 | 0.139427308 |
| 3.385254202 | -2.34505448 | 0.0190243 | 0.139427308 |
| 0.268906653 | -2.345049253 | 0.019024566 | 0.139427308 |
| 3.384954707 | 2.345032675 | 0.019025412 | 0.139427308 |
| 0.203440857 | -2.345029061 | 0.019025597 | 0.139427308 |
| 0.350201307 | 2.34495138 | 0.019029561 | 0.139431228 |
| 0.709498451 | 2.344659677 | 0.019044454 | 0.139515208 |
| 3.384956352 | 2.344588379 | 0.019048096 | 0.139516748 |
| 0.382546716 | -2.344483038 | 0.019053477 | 0.139531029 |
| 0.139117972 | -2.343810358 | 0.019087874 | 0.139708514 |
| 0.210643393 | -2.343809145 | 0.019087936 | 0.139708514 |
| 0.332139981 | -2.343807469 | 0.019088022 | 0.139708514 |
| 0.136812447 | -2.343649897 | 0.019096087 | 0.139742389 |
| 3.38526099 | -2.343517051 | 0.019102889 | 0.139758555 |
| 0.526131655 | -2.34345526 | 0.019106054 | 0.139758555 |
| 0.114926716 | -2.34336186 | 0.019110838 | 0.139758555 |
| 0.172521189 | -2.343338276 | 0.019112046 | 0.139758555 |
| 0.095607178 | -2.343134649 | 0.019122481 | 0.139796662 |
| 0.231423983 | 2.343102394 | 0.019124134 | 0.139796662 |
| 0.244093572 | 2.342832121 | 0.019137992 | 0.139799529 |
| 0.074891536 | 2.34282723 | 0.019138243 | 0.139799529 |
| 3.384963056 | 2.342782303 | 0.019140548 | 0.139799529 |
| 3.384963056 | 2.342782303 | 0.019140548 | 0.139799529 |
| 0.17806568 | -2.342759485 | 0.019141718 | 0.139799529 |
| 0.263614934 | -2.342590846 | 0.019150371 | 0.139818778 |
| 3.385265166 | -2.342574081 | 0.019151232 | 0.139818778 |
| 0.130720356 | -2.342409465 | 0.019159682 | 0.139855358 |
| 0.117707211 | 2.342240386 | 0.019168364 | 0.139893621 |
| 0.134838731 | 2.342004933 | 0.019180461 | 0.139943362 |
| 3.385267982 | -2.341939306 | 0.019183834 | 0.139943362 |
| 0.166172345 | 2.341906786 | 0.019185506 | 0.139943362 |
| 0.148821365 | -2.341746624 | 0.01919374 | 0.139978312 |
| 3.385270168 | -2.341447231 | 0.019209141 | 0.140065506 |
| 0.14213779 | 2.341360563 | 0.019213601 | 0.140072908 |
| 0.572304562 | 2.341265512 | 0.019218494 | 0.140083459 |
| 0.084437445 | -2.341158673 | 0.019223995 | 0.140086777 |

| | | | |
|---|---|---|---|
| 0.337283704 | -2.341122837 | 0.01922584 | 0.140086777 |
| 0.135447121 | 2.340929114 | 0.019235819 | 0.140134371 |
| 0.143188481 | -2.340784775 | 0.019243257 | 0.140163441 |
| 0.13748149 | 2.340379408 | 0.019264159 | 0.140275455 |
| 0.299428369 | -2.340352719 | 0.019265535 | 0.140275455 |
| 0.552957242 | -2.340163721 | 0.019275288 | 0.140321336 |
| 0.495408751 | -2.340087837 | 0.019279205 | 0.140324726 |
| 0.144036737 | -2.339708029 | 0.01929882 | 0.140442356 |
| 0.20675787 | 2.339632875 | 0.019302704 | 0.140445478 |
| 0.660494537 | -2.33941885 | 0.019313767 | 0.140500829 |
| 0.123584102 | -2.339190744 | 0.019325564 | 0.140561499 |
| 0.995562983 | 2.339073602 | 0.019331625 | 0.140580432 |
| 0.122300584 | -2.338740545 | 0.019348865 | 0.140676416 |
| 0.592933184 | -2.338684968 | 0.019351744 | 0.140676416 |
| 3.38498 | 2.338251412 | 0.01937421 | 0.140814556 |
| 0.239009569 | -2.338058826 | 0.019384197 | 0.140861961 |
| 0.17311596 | 2.33788092 | 0.019393426 | 0.140899956 |
| 0.12928988 | 2.337824457 | 0.019396356 | 0.140899956 |
| 3.385288591 | -2.337322483 | 0.019422422 | 0.141064103 |
| 0.157245376 | -2.337154868 | 0.019431133 | 0.141102161 |
| 0.095210576 | 2.337016508 | 0.019438326 | 0.141108403 |
| 0.091305236 | 2.337004817 | 0.019438934 | 0.141108403 |
| 3.385290991 | -2.336788036 | 0.019450208 | 0.141154059 |
| 0.386726033 | 2.336750391 | 0.019452167 | 0.141154059 |
| 0.801636683 | 2.336599719 | 0.019460007 | 0.141185755 |
| 0.114360219 | 2.336429743 | 0.019468855 | 0.141201906 |
| 0.184205589 | 2.336408904 | 0.01946994 | 0.141201906 |
| 0.867787876 | -2.336356827 | 0.019472652 | 0.141201906 |
| 0.139440764 | 2.336184305 | 0.019481638 | 0.141241875 |
| 0.126647555 | -2.336093317 | 0.019486379 | 0.141251057 |
| 3.384988653 | 2.335955691 | 0.019493551 | 0.14127786 |
| 3.384989284 | 2.335788888 | 0.019502247 | 0.141315694 |
| 0.646844462 | -2.335714261 | 0.019506139 | 0.141318708 |
| 0.218489477 | -2.335368546 | 0.019524176 | 0.141424185 |
| 0.318235525 | -2.335064344 | 0.01954006 | 0.141514027 |
| 0.297768028 | -2.334992901 | 0.019543792 | 0.141515847 |
| 0.425873009 | 2.334287412 | 0.019580677 | 0.141757689 |
| 3.384995484 | 2.334152362 | 0.019587745 | 0.141783612 |
| 0.183008206 | 2.33402594 | 0.019594364 | 0.141806272 |
| 0.297340466 | -2.333810409 | 0.019605652 | 0.141862362 |
| 0.151842438 | -2.333744316 | 0.019609114 | 0.141862362 |
| 3.385305016 | -2.333678141 | 0.019612581 | 0.141862362 |
| 0.207338042 | 2.333432045 | 0.019625481 | 0.141929776 |
| 0.096660375 | 2.333351025 | 0.019629729 | 0.141929776 |
| 0.301201787 | -2.3333006 | 0.019632374 | 0.141929776 |

| | | | |
|---|---|---|---|
| 0.155032953 | 2.332979476 | 0.019649223 | 0.142026327 |
| 0.298209916 | 2.332691052 | 0.019664366 | 0.142110522 |
| 0.080248295 | 2.332527077 | 0.01967298 | 0.142140718 |
| 3.38500185 | 2.332478429 | 0.019675536 | 0.142140718 |
| 0.187630528 | 2.332276261 | 0.019686163 | 0.142192218 |
| 0.053546155 | 2.332148149 | 0.019692899 | 0.142215609 |
| 0.166021715 | -2.331512362 | 0.019726359 | 0.142386662 |
| 1.801253569 | 2.331484382 | 0.019727833 | 0.142386662 |
| 0.280816891 | 2.331475157 | 0.019728319 | 0.142386662 |
| 0.168836098 | 2.331431977 | 0.019730593 | 0.142386662 |
| 0.119593371 | 2.331260029 | 0.019739653 | 0.14242676 |
| 0.232627123 | -2.331118808 | 0.019747096 | 0.142455185 |
| 0.373309459 | -2.33085477 | 0.019761019 | 0.142522202 |
| 1.112605924 | -2.330809698 | 0.019763397 | 0.142522202 |
| 0.643969199 | -2.330539587 | 0.01977765 | 0.142599699 |
| 0.191601786 | -2.330322153 | 0.019789131 | 0.142657177 |
| 0.126426621 | -2.330237238 | 0.019793616 | 0.142662337 |
| 0.120377283 | 2.330175747 | 0.019796864 | 0.142662337 |
| 1.017428008 | -2.33000576 | 0.019805847 | 0.142675925 |
| 0.21313458 | -2.329993391 | 0.0198065 | 0.142675925 |
| 0.165642894 | -2.329940856 | 0.019809277 | 0.142675925 |
| 0.348982419 | 2.329871863 | 0.019812925 | 0.142676919 |
| 3.385323979 | -2.3295088 | 0.019832127 | 0.142789912 |
| 0.121142146 | -2.328874245 | 0.019865729 | 0.143006515 |
| 1.224659142 | -2.328699966 | 0.019874966 | 0.14302422 |
| 3.385016329 | 2.328695105 | 0.019875224 | 0.14302422 |
| 0.273724864 | -2.328367253 | 0.019892611 | 0.143124009 |
| 3.385018724 | 2.328072701 | 0.019908244 | 0.143206048 |
| 0.137653567 | -2.328019696 | 0.019911058 | 0.143206048 |
| 0.311372747 | -2.327898625 | 0.019917487 | 0.143226954 |
| 3.38533205 | -2.327746417 | 0.019925573 | 0.143259759 |
| 3.385021713 | 2.327296982 | 0.019949464 | 0.143347241 |
| 0.091352156 | -2.327253783 | 0.019951762 | 0.143347241 |
| 0.519581249 | -2.327253385 | 0.019951783 | 0.143347241 |
| 0.302458491 | -2.32725226 | 0.019951843 | 0.143347241 |
| 0.162604099 | 2.32708469 | 0.019960758 | 0.143368081 |
| 3.385335483 | -2.326998928 | 0.019965322 | 0.143368081 |
| 3.385335483 | -2.326998928 | 0.019965322 | 0.143368081 |
| 0.106824645 | 2.326926607 | 0.019969172 | 0.143370402 |
| 0.264216262 | -2.326018066 | 0.020017587 | 0.143692629 |
| 0.111253529 | -2.325875986 | 0.020025167 | 0.14372167 |
| 0.456201653 | -2.32559206 | 0.020040324 | 0.143805061 |
| 0.380759438 | -2.324855108 | 0.020079709 | 0.144062258 |
| 0.515679109 | 2.324495904 | 0.020098931 | 0.144174723 |
| 0.114417345 | 2.324316681 | 0.020108527 | 0.144215037 |

| | | | |
|---|---|---|---|
| 1.673188752 | 2.324258475 | 0.020111645 | 0.144215037 |
| 0.102477765 | 2.32379031 | 0.020136735 | 0.144343443 |
| 0.133305586 | 2.32376209 | 0.020138249 | 0.144343443 |
| 3.385350589 | -2.323725656 | 0.020140202 | 0.144343443 |
| 0.60822485 | -2.323582057 | 0.020147905 | 0.14436584 |
| 0.081298409 | 2.323535014 | 0.020150429 | 0.14436584 |
| 0.225288425 | -2.323255805 | 0.020165414 | 0.144441507 |
| 0.230823247 | 2.323205869 | 0.020168096 | 0.144441507 |
| 3.385037987 | 2.323097953 | 0.020173891 | 0.144457565 |
| 0.168180323 | -2.32299576 | 0.02017938 | 0.144471428 |
| 0.132131095 | -2.322895141 | 0.020184786 | 0.144476761 |
| 0.224323961 | -2.322849626 | 0.020187232 | 0.144476761 |
| 0.237517584 | -2.32238103 | 0.020212428 | 0.14462334 |
| 0.139793067 | 2.322336436 | 0.020214827 | 0.14462334 |
| 1.330934507 | 2.32219544 | 0.020222414 | 0.144626724 |
| 1.330934507 | 2.32219544 | 0.020222414 | 0.144626724 |
| 0.688240898 | -2.322083736 | 0.020228427 | 0.144643948 |
| 0.065768507 | -2.32201853 | 0.020231938 | 0.144643948 |
| 2.915440208 | -2.321716145 | 0.020248225 | 0.144734939 |
| 3.38536234 | -2.321196406 | 0.020276246 | 0.144909758 |
| 3.385365295 | -2.320562845 | 0.020310449 | 0.145128691 |
| 0.327324916 | -2.320085085 | 0.020336275 | 0.145287695 |
| 3.385050558 | 2.319882365 | 0.020347242 | 0.145320336 |
| 0.071849089 | 2.319868494 | 0.020347992 | 0.145320336 |
| 0.128838525 | -2.319467335 | 0.02036971 | 0.145449891 |
| 0.09352894 | -2.319287024 | 0.020379479 | 0.145494089 |
| 3.385372278 | -2.319069136 | 0.020391288 | 0.145552841 |
| 0.122992078 | -2.318749924 | 0.0204086 | 0.145650843 |
| 0.113834576 | 2.318367698 | 0.020429346 | 0.145759369 |
| 0.138215418 | 2.318337673 | 0.020430976 | 0.145759369 |
| 0.152840088 | -2.317998901 | 0.020449381 | 0.145841745 |
| 3.385377323 | -2.31799308 | 0.020449697 | 0.145841745 |
| 3.385058681 | 2.317817382 | 0.020459248 | 0.14588427 |
| 3.385379151 | -2.317604001 | 0.020470853 | 0.145922706 |
| 0.173742935 | -2.317571825 | 0.020472603 | 0.145922706 |
| 3.385059853 | 2.317520312 | 0.020475406 | 0.145922706 |
| 1.044848106 | 2.317364695 | 0.020483874 | 0.145957473 |
| 3.385062541 | 2.316839664 | 0.020512467 | 0.146135606 |
| 0.252163785 | -2.316223232 | 0.020546083 | 0.146349449 |
| 3.385386317 | -2.316081613 | 0.020553813 | 0.146378863 |
| 0.101716487 | -2.315893007 | 0.020564111 | 0.146426556 |
| 0.231410176 | -2.315803821 | 0.020568983 | 0.146435596 |
| 1.33175607 | 2.315532239 | 0.020583822 | 0.14651559 |
| 0.231411896 | -2.314702315 | 0.020629229 | 0.146813092 |
| 0.566025384 | 2.31462518 | 0.020633454 | 0.146817458 |

| | | | |
|---|---|---|---|
| 0.127314098 | -2.314557871 | 0.020637141 | 0.146817999 |
| 0.063579476 | 2.314342782 | 0.020648927 | 0.146876149 |
| 0.096750182 | -2.314014671 | 0.020666917 | 0.146964118 |
| 0.217277693 | -2.313985393 | 0.020668523 | 0.146964118 |
| 0.20612994 | -2.31372023 | 0.020683073 | 0.147041861 |
| 0.270512634 | 2.31345198 | 0.020697802 | 0.147120845 |
| 3.385076401 | 2.313346992 | 0.020703569 | 0.147136114 |
| 3.385078215 | 2.312891956 | 0.02072858 | 0.147288118 |
| 1.622071978 | -2.312077721 | 0.020773401 | 0.147580801 |
| 0.443585051 | -2.311918532 | 0.020782173 | 0.147617331 |
| 0.121831071 | -2.311393368 | 0.020811137 | 0.14778438 |
| 3.385408705 | -2.311360319 | 0.020812961 | 0.14778438 |
| 0.200384796 | -2.311201634 | 0.02082172 | 0.147820761 |
| 0.143611739 | -2.311086265 | 0.02082809 | 0.147829352 |
| 0.47175271 | 2.310980401 | 0.020833937 | 0.147829352 |
| 1.023816033 | -2.310967222 | 0.020834665 | 0.147829352 |
| 0.380362756 | -2.310870969 | 0.020839983 | 0.147829352 |
| 0.127546876 | -2.310850575 | 0.02084111 | 0.147829352 |
| 0.142305183 | 2.310692017 | 0.020849873 | 0.14786571 |
| 0.189484581 | -2.310424093 | 0.020864687 | 0.147944964 |
| 3.385088724 | 2.310265247 | 0.020873474 | 0.147981464 |
| 0.159918497 | -2.310118871 | 0.020881574 | 0.148013081 |
| 0.53391222 | 2.309828263 | 0.020897664 | 0.148101311 |
| 0.903189055 | -2.309744082 | 0.020902327 | 0.14810854 |
| 0.148317196 | 2.309436661 | 0.020919363 | 0.148203423 |
| 0.284218945 | -2.30916132 | 0.020934631 | 0.148285754 |
| 3.385419988 | -2.30900062 | 0.020943547 | 0.148323067 |
| 0.067014271 | 2.308723927 | 0.020958906 | 0.148368467 |
| 3.385095054 | 2.308690747 | 0.020960748 | 0.148368467 |
| 0.19332752 | -2.308687923 | 0.020960905 | 0.148368467 |
| 0.26345587 | 2.308137445 | 0.020991493 | 0.148536233 |
| 0.103232141 | -2.308129894 | 0.020991913 | 0.148536233 |
| 3.385424721 | -2.308014436 | 0.020998334 | 0.148555811 |
| 0.154858485 | 2.307863519 | 0.021006729 | 0.148589348 |
| 0.644272826 | 2.307660742 | 0.021018013 | 0.148643309 |
| 0.156653624 | 2.30700987 | 0.02105427 | 0.148873827 |
| 0.467916706 | -2.306637435 | 0.021075041 | 0.148994785 |
| 0.211528309 | -2.306384077 | 0.021089181 | 0.149068831 |
| 3.385105429 | 2.306122833 | 0.02110377 | 0.149146024 |
| 0.135691365 | -2.305838334 | 0.021119667 | 0.149232436 |
| 3.385107318 | 2.305656834 | 0.021129815 | 0.149257447 |
| 0.218205631 | -2.305643704 | 0.021130549 | 0.149257447 |
| 0.429694766 | 2.305517079 | 0.021137631 | 0.149281538 |
| 3.385110207 | 2.304945251 | 0.02116964 | 0.149394216 |
| 3.385439724 | -2.304903738 | 0.021171965 | 0.149394216 |

| | | | |
|---|---|---|---|
| 0.21432331 | -2.304890571 | 0.021172703 | 0.149394216 |
| 3.385439853 | -2.304876909 | 0.021173468 | 0.149394216 |
| 0.209720435 | 2.304854895 | 0.021174701 | 0.149394216 |
| 3.38544004 | -2.304838276 | 0.021175633 | 0.149394216 |
| 0.930220419 | 2.304685287 | 0.021184205 | 0.149401313 |
| 0.389163723 | 2.304630346 | 0.021187285 | 0.149401313 |
| 3.385441373 | -2.304563021 | 0.021191059 | 0.149401313 |
| 0.351447835 | 2.304499139 | 0.021194641 | 0.149401313 |
| 3.385112048 | 2.304492526 | 0.021195011 | 0.149401313 |
| 0.309155227 | 2.304236017 | 0.021209398 | 0.149476811 |
| 0.290012769 | 2.304056921 | 0.021219449 | 0.149521723 |
| 0.145776786 | 2.303474538 | 0.021252158 | 0.14972626 |
| 0.256412959 | 2.303333743 | 0.021260072 | 0.149748061 |
| 3.385447557 | -2.303288455 | 0.021262619 | 0.149748061 |
| 0.151633513 | 2.303036863 | 0.021276769 | 0.149821766 |
| 3.385449268 | -2.302936388 | 0.021282422 | 0.149835624 |
| 0.1615141 | 2.302752135 | 0.021292793 | 0.149882683 |
| 0.346233359 | -2.302538034 | 0.021304849 | 0.149941588 |
| 0.224259501 | -2.301957467 | 0.021337571 | 0.150145891 |
| 0.072752247 | 2.301573325 | 0.021359246 | 0.150272404 |
| 0.118700668 | 2.301350359 | 0.021371835 | 0.150334963 |
| 3.385459765 | -2.300783069 | 0.021403896 | 0.15053444 |
| 0.431977728 | 2.300190554 | 0.021437427 | 0.150744188 |
| 0.20967818 | 2.299505238 | 0.021476266 | 0.150991187 |
| 3.385466366 | -2.299434549 | 0.021480276 | 0.150993268 |
| 3.385133167 | 2.299331755 | 0.021486108 | 0.151008155 |
| 0.065618104 | 2.299240001 | 0.021491315 | 0.151018644 |
| 1.517705387 | 2.298873513 | 0.021512123 | 0.15113874 |
| 3.385136205 | 2.298594586 | 0.021527971 | 0.151223956 |
| 3.385471276 | -2.298434169 | 0.021537091 | 0.151241203 |
| 0.301036037 | -2.298420527 | 0.021537866 | 0.151241203 |
| 0.167724384 | 2.298339979 | 0.021542447 | 0.151247246 |
| 0.339965812 | 2.29802564 | 0.02156033 | 0.151346666 |
| 0.099199002 | 2.297893283 | 0.021567864 | 0.151373417 |
| 0.300023009 | -2.297755725 | 0.021575696 | 0.151402252 |
| 0.093117641 | 2.297624872 | 0.021583149 | 0.151423903 |
| 0.359153169 | -2.297570786 | 0.02158623 | 0.151423903 |
| 0.33867513 | -2.296760046 | 0.021632462 | 0.151722035 |
| 0.422826019 | -2.296218616 | 0.021663385 | 0.15191271 |
| 0.161837063 | -2.295947267 | 0.021678897 | 0.151993433 |
| 3.385147408 | 2.295886485 | 0.021682373 | 0.151993433 |
| 3.385149198 | 2.295455403 | 0.021707039 | 0.152118092 |
| 0.244208587 | -2.295444937 | 0.021707639 | 0.152118092 |
| 0.075252975 | -2.295210539 | 0.021721061 | 0.152185924 |
| 0.400736752 | -2.294313117 | 0.02177252 | 0.152502284 |

| | | | |
|---|---|---|---|
| 0.295902173 | -2.294286337 | 0.021774057 | 0.152502284 |
| 0.245415289 | -2.29422693 | 0.021777467 | 0.152502284 |
| 0.348080104 | -2.293951589 | 0.02179328 | 0.152586734 |
| 0.498647658 | 2.293396049 | 0.021825214 | 0.152784013 |
| 0.194135254 | 2.293217705 | 0.021835474 | 0.152811567 |
| 3.38549717 | -2.29319698 | 0.021836667 | 0.152811567 |
| 3.385159573 | 2.292965274 | 0.021850004 | 0.152857147 |
| 0.151818745 | -2.292917083 | 0.021852779 | 0.152857147 |
| 3.385498708 | -2.29288791 | 0.021854459 | 0.152857147 |
| 3.3854997 | -2.292688675 | 0.021865935 | 0.152911109 |
| 3.385161345 | 2.292541583 | 0.021874411 | 0.152944075 |
| 0.698140232 | 2.292369689 | 0.02188432 | 0.152977149 |
| 0.655842111 | 2.292328989 | 0.021886666 | 0.152977149 |
| 3.385501965 | -2.292234131 | 0.021892136 | 0.152989083 |
| 0.344931133 | 2.291985433 | 0.021906484 | 0.153063038 |
| 0.173750662 | -2.291906944 | 0.021911013 | 0.153068383 |
| 1.642767677 | 2.291484394 | 0.021935413 | 0.153212513 |
| 0.249830331 | -2.291315421 | 0.021945177 | 0.153252015 |
| 0.382313755 | 2.291256074 | 0.021948608 | 0.153252015 |
| 1.438255132 | -2.290876122 | 0.021970579 | 0.153379089 |
| 3.385168748 | 2.290775127 | 0.021976423 | 0.153393376 |
| 1.060513769 | -2.290710353 | 0.021980171 | 0.153393376 |
| 0.225764954 | -2.290476868 | 0.021993688 | 0.153461364 |
| 0.440477785 | -2.290078859 | 0.022016746 | 0.15359589 |
| 0.06912509 | -2.289945936 | 0.022024451 | 0.153623285 |
| 0.212474936 | -2.289827482 | 0.022031319 | 0.153644834 |
| 0.105017669 | 2.28966674 | 0.022040643 | 0.153663209 |
| 0.298302653 | 2.289651743 | 0.022041513 | 0.153663209 |
| 0.304049044 | -2.289367511 | 0.022058008 | 0.153751842 |
| 0.342715869 | 2.289223213 | 0.022066387 | 0.153780751 |
| 3.385517317 | -2.289165812 | 0.02206972 | 0.153780751 |
| 0.489193073 | 2.288761225 | 0.02209323 | 0.153898768 |
| 3.385519436 | -2.288744055 | 0.022094228 | 0.153898768 |
| 0.58284413 | -2.288615186 | 0.022101721 | 0.153924591 |
| 0.115818877 | 2.287863675 | 0.022145461 | 0.154179006 |
| 0.063251471 | 2.287857244 | 0.022145836 | 0.154179006 |
| 1.804569522 | -2.287646637 | 0.022158108 | 0.154232509 |
| 3.385182154 | 2.287595164 | 0.022161108 | 0.154232509 |
| 3.38518335 | 2.287312598 | 0.022177584 | 0.154320759 |
| 0.695053234 | -2.286889671 | 0.022202264 | 0.154466057 |
| 3.385532077 | -2.286236431 | 0.022240431 | 0.15470512 |
| 0.069820586 | 2.28592463 | 0.022258668 | 0.154805497 |
| 0.186870479 | 2.285585799 | 0.022278502 | 0.154909183 |
| 0.109620138 | 2.285539776 | 0.022281197 | 0.154909183 |
| 3.385192274 | 2.285210177 | 0.022300507 | 0.155016927 |

| | | | |
| --- | --- | --- | --- |
| 0.133268439 | -2.285116725 | 0.022305984 | 0.155028498 |
| 3.385193687 | 2.284878058 | 0.022319979 | 0.155069083 |
| 0.660324912 | 2.284871581 | 0.022320359 | 0.155069083 |
| 0.331052002 | -2.284822023 | 0.022323266 | 0.155069083 |
| 3.385194724 | 2.284634678 | 0.022334258 | 0.155114503 |
| 0.0968198 | -2.284535098 | 0.022340102 | 0.155114503 |
| 0.384834545 | -2.284479927 | 0.022343341 | 0.155114503 |
| 0.27519456 | 2.284450563 | 0.022345065 | 0.155114503 |
| 0.754537003 | -2.284304502 | 0.022353641 | 0.155147551 |
| 3.385542876 | -2.284105637 | 0.022365323 | 0.155202136 |
| 3.385545337 | -2.283621555 | 0.022393782 | 0.155373103 |
| 0.513195894 | 2.283518518 | 0.022399843 | 0.155388642 |
| 0.368618345 | 2.283213577 | 0.022417791 | 0.15546418 |
| 0.119186521 | -2.283203571 | 0.02241838 | 0.15546418 |
| 0.174691395 | -2.282432044 | 0.022463845 | 0.155752903 |
| 3.385204545 | 2.282335714 | 0.022469528 | 0.155765738 |
| 3.385553027 | -2.282112553 | 0.022482696 | 0.155830456 |
| 0.383308991 | 2.281989042 | 0.022489987 | 0.155854423 |
| 0.062151717 | -2.281833585 | 0.022499167 | 0.155891469 |
| 0.217630311 | -2.281595186 | 0.022513251 | 0.155962475 |
| 1.224975851 | -2.281424209 | 0.022523357 | 0.155987332 |
| 3.385208538 | 2.281404662 | 0.022524512 | 0.155987332 |
| 3.38521067 | 2.28090821 | 0.022553879 | 0.156125989 |
| 0.414494666 | 2.280876203 | 0.022555773 | 0.156125989 |
| 0.317608517 | -2.280871457 | 0.022556054 | 0.156125989 |
| 0.152810524 | 2.280219042 | 0.022594701 | 0.156366866 |
| 0.11280606 | 2.279896868 | 0.022613806 | 0.156472451 |
| 0.102476623 | -2.279694625 | 0.022625806 | 0.156503397 |
| 0.176908238 | -2.279674825 | 0.022626981 | 0.156503397 |
| 0.242148095 | -2.2796269 | 0.022629826 | 0.156503397 |
| 1.223127604 | 2.279389938 | 0.022643896 | 0.15655509 |
| 1.075061691 | 2.279369421 | 0.022645114 | 0.15655509 |
| 0.272525671 | -2.279306491 | 0.022648852 | 0.15655509 |
| 3.385218534 | 2.279082373 | 0.022662169 | 0.156567238 |
| 3.385218534 | 2.279082373 | 0.022662169 | 0.156567238 |
| 3.385218534 | 2.279082373 | 0.022662169 | 0.156567238 |
| 0.287205464 | -2.27890496 | 0.022672716 | 0.156567238 |
| 0.160449649 | 2.278809126 | 0.022678414 | 0.156567238 |
| 0.212325244 | -2.278800056 | 0.022678954 | 0.156567238 |
| 0.647092378 | 2.278771628 | 0.022680644 | 0.156567238 |
| 0.16339439 | 2.278746591 | 0.022682133 | 0.156567238 |
| 1.099100247 | -2.278693905 | 0.022685267 | 0.156567238 |
| 0.22071338 | -2.278514729 | 0.022695928 | 0.156614229 |
| 0.576699321 | 2.278184847 | 0.022715567 | 0.156723148 |
| 0.092315468 | 2.277976224 | 0.022727994 | 0.156781204 |

| | | | |
| --- | --- | --- | --- |
| 0.348247503 | -2.277864555 | 0.022734649 | 0.156781204 |
| 0.191895989 | 2.277849437 | 0.02273555 | 0.156781204 |
| 0.496822981 | -2.276983833 | 0.022787191 | 0.157110669 |
| 0.183803377 | 2.276203193 | 0.022833851 | 0.157405682 |
| 0.159010461 | -2.27612502 | 0.022838528 | 0.157411234 |
| 0.565619838 | 2.275876509 | 0.022853402 | 0.157487053 |
| 0.389834083 | 2.275559006 | 0.022872417 | 0.157555312 |
| 0.237290482 | -2.275490233 | 0.022876538 | 0.157555312 |
| 0.443872741 | 2.275460055 | 0.022878346 | 0.157555312 |
| 3.385587346 | -2.275441632 | 0.02287945 | 0.157555312 |
| 0.500799485 | -2.275311397 | 0.022887256 | 0.157555312 |
| 0.263781754 | 2.275298794 | 0.022888012 | 0.157555312 |
| 0.071495505 | -2.275258405 | 0.022890433 | 0.157555312 |
| 0.120229066 | 2.274413222 | 0.022941153 | 0.157877692 |
| 0.595929487 | -2.274146912 | 0.022957155 | 0.157961077 |
| 0.091801332 | 2.273850611 | 0.02297497 | 0.158056909 |
| 3.385597592 | -2.273469883 | 0.022997879 | 0.158187746 |
| 0.18170284 | -2.273167376 | 0.023016095 | 0.158280926 |
| 0.337138738 | 2.273108645 | 0.023019634 | 0.158280926 |
| 0.619921097 | -2.273051031 | 0.023023105 | 0.158280926 |
| 3.385600804 | -2.272853667 | 0.023035 | 0.15831334 |
| 0.21023229 | -2.272751775 | 0.023041143 | 0.15831334 |
| 0.231584682 | -2.272720976 | 0.023043 | 0.15831334 |
| 3.385601738 | -2.272674642 | 0.023045794 | 0.15831334 |
| 0.130591819 | 2.272649857 | 0.023047289 | 0.15831334 |
| 0.982984925 | -2.272408912 | 0.023061824 | 0.158373441 |
| 0.106032423 | -2.272375691 | 0.023063829 | 0.158373441 |
| 0.264433299 | -2.272280491 | 0.023069574 | 0.158386146 |
| 3.385248481 | 2.272199627 | 0.023074456 | 0.158392913 |
| 0.051613836 | 2.271415247 | 0.023121852 | 0.15869147 |
| 0.186830202 | -2.271316496 | 0.023127825 | 0.158705675 |
| 0.270395227 | 2.271098237 | 0.023141032 | 0.158769502 |
| 0.404367505 | 2.270876779 | 0.023154438 | 0.158834681 |
| 0.437942604 | 2.270762496 | 0.023161359 | 0.158855356 |
| 0.36005649 | -2.270553969 | 0.023173993 | 0.158915196 |
| 3.385256394 | 2.270399318 | 0.023183366 | 0.158927566 |
| 0.114874357 | 2.270395218 | 0.023183614 | 0.158927566 |
| 3.38525724 | 2.270207229 | 0.023195013 | 0.158954217 |
| 3.385257263 | 2.27020214 | 0.023195321 | 0.158954217 |
| 0.110236942 | 2.269817878 | 0.023218635 | 0.159052713 |
| 0.30238054 | -2.269799164 | 0.023219771 | 0.159052713 |
| 0.275322528 | 2.269725661 | 0.023224233 | 0.159052713 |
| 0.428778145 | -2.2697074 | 0.023225342 | 0.159052713 |
| 0.133506736 | -2.269469513 | 0.023239789 | 0.159124848 |
| 3.385620192 | -2.269152795 | 0.023259036 | 0.159229816 |

| | | | |
|---|---|---|---|
| 3.38562158 | -2.268889091 | 0.023275071 | 0.159312769 |
| 0.302533091 | -2.268529881 | 0.02329693 | 0.159435493 |
| 0.116091615 | 2.268460022 | 0.023301183 | 0.159435493 |
| 3.38562415 | -2.268401029 | 0.023304775 | 0.159435493 |
| 1.649964867 | 2.268336803 | 0.023308686 | 0.159435493 |
| 0.205441216 | 2.267969424 | 0.02333107 | 0.159561759 |
| 0.225333368 | -2.267860693 | 0.023337699 | 0.159580248 |
| 3.385270982 | 2.267100071 | 0.023384113 | 0.159870737 |
| 0.762825842 | -2.266828178 | 0.023400724 | 0.159957404 |
| 0.150276759 | 2.266452419 | 0.023423697 | 0.160065764 |
| 0.086049453 | 2.266440109 | 0.02342445 | 0.160065764 |
| 3.385274476 | 2.266313509 | 0.023432195 | 0.160086749 |
| 0.106854763 | 2.266261194 | 0.023435396 | 0.160086749 |
| 3.385637093 | -2.265952391 | 0.023454298 | 0.160180323 |
| 0.257110495 | -2.2659087 | 0.023456974 | 0.160180323 |
| 0.133231415 | 2.265821271 | 0.023462328 | 0.16018224 |
| 0.607664878 | -2.265775469 | 0.023465134 | 0.16018224 |
| 0.122613428 | -2.265528828 | 0.023480247 | 0.1602585 |
| 0.456661938 | 2.265442576 | 0.023485534 | 0.160267681 |
| 0.998392677 | -2.265350837 | 0.023491159 | 0.160279163 |
| 0.124621482 | -2.265199534 | 0.023500438 | 0.16031557 |
| 0.270987385 | -2.264420436 | 0.023548268 | 0.160571006 |
| 0.184744231 | -2.264369481 | 0.023551399 | 0.160571006 |
| 0.561531903 | -2.264357543 | 0.023552133 | 0.160571006 |
| 0.155797911 | 2.264332389 | 0.023553679 | 0.160571006 |
| 0.622593438 | -2.264171515 | 0.023563568 | 0.16061149 |
| 0.609630098 | -2.263756838 | 0.023589075 | 0.160758396 |
| 0.492517353 | -2.263414494 | 0.02361015 | 0.16087506 |
| 0.132016675 | 2.263323809 | 0.023615736 | 0.160886156 |
| 0.115961406 | 2.262797529 | 0.023648173 | 0.16103137 |
| 0.135301018 | -2.26275254 | 0.023650948 | 0.16103137 |
| 0.808765885 | 2.262730853 | 0.023652286 | 0.16103137 |
| 0.248215748 | 2.262721 | 0.023652893 | 0.16103137 |
| 0.534018974 | -2.262528089 | 0.023664795 | 0.161068565 |
| 0.293328835 | -2.262472666 | 0.023668216 | 0.161068565 |
| 3.385291779 | 2.262439847 | 0.023670241 | 0.161068565 |
| 3.385658448 | -2.261942478 | 0.023700957 | 0.161243942 |
| 0.257021545 | -2.261894113 | 0.023703946 | 0.161243942 |
| 0.19101403 | 2.261603433 | 0.023721916 | 0.161339185 |
| 2.183151569 | -2.261459198 | 0.023730837 | 0.161357579 |
| 0.130576576 | 2.26143138 | 0.023732557 | 0.161357579 |
| 0.284179401 | 2.261142421 | 0.023750439 | 0.161452158 |
| 3.385663415 | -2.2610152 | 0.023758316 | 0.161478704 |
| 0.519618271 | -2.260844964 | 0.023768859 | 0.161523362 |
| 0.587807214 | -2.260381314 | 0.023797595 | 0.161691615 |

| | | | |
| --- | --- | --- | --- |
| 0.129037345 | 2.259856817 | 0.023830139 | 0.161885678 |
| 0.773782172 | 2.259767808 | 0.023835665 | 0.161896172 |
| 0.251708671 | 2.259442854 | 0.023855851 | 0.161985946 |
| 0.43409236 | 2.259426768 | 0.023856851 | 0.161985946 |
| 0.072428458 | 2.259167575 | 0.023872963 | 0.16206828 |
| 1.282595585 | 2.258899479 | 0.023889638 | 0.162154411 |
| 0.202963253 | -2.258591939 | 0.02390878 | 0.162257247 |
| 0.424017168 | -2.258517448 | 0.023913418 | 0.16226164 |
| 3.385309843 | 2.258432856 | 0.023918686 | 0.162270306 |
| 3.38531044 | 2.258301182 | 0.023926889 | 0.162298872 |
| 3.385682315 | -2.257504825 | 0.023976548 | 0.162571081 |
| 0.612822966 | -2.257478739 | 0.023978177 | 0.162571081 |
| 0.187214753 | -2.257453154 | 0.023979774 | 0.162571081 |
| 0.082128525 | 2.257401262 | 0.023983013 | 0.162571081 |
| 0.086940699 | 2.257301151 | 0.023989263 | 0.162586343 |
| 0.251779494 | 2.257064295 | 0.024004058 | 0.162651256 |
| 0.16056325 | -2.256957909 | 0.024010705 | 0.162651256 |
| 1.664692178 | 2.256955708 | 0.024010843 | 0.162651256 |
| 0.257033185 | 2.256796619 | 0.024020786 | 0.162691508 |
| 0.309400445 | -2.256697321 | 0.024026994 | 0.162706452 |
| 0.637448725 | 2.256625193 | 0.024031505 | 0.162709895 |
| 0.689193717 | 2.256042733 | 0.024067955 | 0.162929556 |
| 0.16275724 | 2.255921279 | 0.024075562 | 0.1629332 |
| 0.725087884 | -2.255906169 | 0.024076508 | 0.1629332 |
| 0.204463498 | -2.255688799 | 0.024090128 | 0.162998237 |
| 0.400785579 | -2.25556292 | 0.024098018 | 0.163024493 |
| 0.20716736 | 2.255360459 | 0.024110713 | 0.163083239 |
| 0.115098284 | -2.25515837 | 0.02412339 | 0.163115165 |
| 0.271714401 | -2.255157311 | 0.024123456 | 0.163115165 |
| 0.484963344 | -2.25486774 | 0.024141632 | 0.163210918 |
| 0.371046798 | 2.254579066 | 0.024159763 | 0.163293065 |
| 0.122704568 | -2.2545464 | 0.024161815 | 0.163293065 |
| 0.397157232 | 2.254446116 | 0.024168117 | 0.163308509 |
| 0.261304036 | -2.25427495 | 0.024178876 | 0.163354063 |
| 0.655249108 | -2.253773754 | 0.024210405 | 0.163539896 |
| 0.239734591 | -2.253577596 | 0.024222754 | 0.163596135 |
| 0.451554604 | -2.253433177 | 0.02423185 | 0.163630384 |
| 0.496844602 | 2.253317074 | 0.024239164 | 0.163652595 |
| 0.431960141 | -2.253159641 | 0.024249085 | 0.163692396 |
| 3.385708634 | -2.252663772 | 0.024280357 | 0.163876286 |
| 3.385336551 | 2.252576396 | 0.024285871 | 0.163886296 |
| 3.385710491 | -2.252324367 | 0.024301781 | 0.16396645 |
| 0.233788836 | -2.252019005 | 0.024321071 | 0.164069372 |
| 3.385341053 | 2.251596907 | 0.024347757 | 0.164222146 |
| 0.12447963 | -2.250918897 | 0.024390675 | 0.164476765 |

| | | | |
|---|---|---|---|
| 0.169556298 | -2.250848569 | 0.02439513 | 0.164476765 |
| 3.385344942 | 2.250752872 | 0.024401194 | 0.164476765 |
| 0.661265709 | 2.250613989 | 0.024409997 | 0.164476765 |
| 0.760752873 | -2.250608941 | 0.024410317 | 0.164476765 |
| 0.133023697 | 2.250561644 | 0.024413315 | 0.164476765 |
| 0.219209914 | -2.250553608 | 0.024413825 | 0.164476765 |
| 0.203764654 | -2.250234933 | 0.024434036 | 0.164585658 |
| 0.277735273 | -2.24996395 | 0.024451234 | 0.16467422 |
| 3.385724574 | -2.249758314 | 0.024464292 | 0.16472255 |
| 0.324010992 | -2.249723341 | 0.024466513 | 0.16472255 |
| 0.323062078 | 2.249636118 | 0.024472054 | 0.164732576 |
| 0.119574728 | 2.249478299 | 0.024482082 | 0.164772801 |
| 3.385728442 | -2.249056145 | 0.024508924 | 0.164878549 |
| 3.385728442 | -2.249056145 | 0.024508924 | 0.164878549 |
| 0.132089282 | -2.249039865 | 0.02450996 | 0.164878549 |
| 3.385730158 | -2.248744962 | 0.024528727 | 0.164977498 |
| 0.980466708 | 2.248323248 | 0.024555585 | 0.165130828 |
| 3.385357968 | 2.247937138 | 0.024580199 | 0.165266798 |
| 0.607585192 | -2.247856786 | 0.024585323 | 0.165266798 |
| 0.05872583 | 2.247752398 | 0.024591983 | 0.165266798 |
| 3.385735648 | -2.247751129 | 0.024592064 | 0.165266798 |
| 0.096369728 | 2.247596029 | 0.024601961 | 0.165305988 |
| 0.138808503 | 2.247478333 | 0.024609474 | 0.165329145 |
| 0.10515551 | -2.247311536 | 0.024620124 | 0.16537337 |
| 0.240041804 | -2.246214775 | 0.024690254 | 0.16581704 |
| 0.596533833 | -2.246059229 | 0.024700214 | 0.165856535 |
| 0.439466998 | -2.245856002 | 0.024713233 | 0.165916549 |
| 0.10075778 | 2.24572098 | 0.024721885 | 0.165947238 |
| 0.720577521 | -2.245394614 | 0.024742811 | 0.166060285 |
| 3.385372552 | 2.244806629 | 0.024780549 | 0.166274967 |
| 3.385752199 | -2.244768819 | 0.024782977 | 0.166274967 |
| 0.075309266 | -2.244427321 | 0.02480492 | 0.166394728 |
| 0.137471539 | -2.244311414 | 0.024812372 | 0.166417256 |
| 0.139910616 | -2.244124496 | 0.024824392 | 0.166436027 |
| 0.182280023 | -2.244097414 | 0.024826134 | 0.166436027 |
| 0.278658401 | -2.244076946 | 0.024827451 | 0.166436027 |
| 3.385757257 | -2.243861624 | 0.024841306 | 0.166501454 |
| 0.086960769 | -2.243600875 | 0.024858093 | 0.166586508 |
| 0.398742043 | -2.243449352 | 0.024867852 | 0.166624447 |
| 0.162699638 | -2.243145109 | 0.024887459 | 0.166728339 |
| 0.252072249 | 2.242875199 | 0.024904863 | 0.166817453 |
| 0.114685491 | 2.242799726 | 0.024909732 | 0.166822581 |
| 0.322268841 | 2.242601103 | 0.024922549 | 0.16683879 |
| 0.062875949 | 2.242583291 | 0.024923699 | 0.16683879 |
| 0.666823963 | -2.242476231 | 0.02493061 | 0.16683879 |

| | | | |
|---|---|---|---|
| 0.094745344 | -2.242434019 | 0.024933335 | 0.16683879 |
| 0.195620458 | -2.242384967 | 0.024936503 | 0.16683879 |
| 0.341350283 | -2.242380774 | 0.024936773 | 0.16683879 |
| 0.386915202 | 2.242131305 | 0.024952887 | 0.166919133 |
| 3.385385754 | 2.241992223 | 0.024961875 | 0.166951787 |
| 0.191919474 | -2.241928072 | 0.024966021 | 0.166952056 |
| 3.385387606 | 2.241598853 | 0.02498731 | 0.167066939 |
| 0.367687595 | 2.241398697 | 0.025000261 | 0.16709875 |
| 0.42932712 | -2.241392703 | 0.025000649 | 0.16709875 |
| 3.3857714 | -2.241334781 | 0.025004398 | 0.16709875 |
| 0.244424657 | -2.240944348 | 0.02502968 | 0.167240219 |
| 3.385774449 | -2.240792058 | 0.025039548 | 0.16727866 |
| 3.385776485 | -2.240429902 | 0.025063027 | 0.167355372 |
| 0.284899852 | -2.24042604 | 0.025063277 | 0.167355372 |
| 0.089353441 | -2.240424474 | 0.025063379 | 0.167355372 |
| 0.067960733 | 2.239750318 | 0.025107137 | 0.167620028 |
| 1.25561375 | 2.239312597 | 0.025135584 | 0.167782395 |
| 0.250569103 | -2.238595359 | 0.025182256 | 0.168066347 |
| 3.385402587 | 2.238430344 | 0.025193005 | 0.168110487 |
| 0.107897615 | 2.238112125 | 0.025213744 | 0.168221269 |
| 0.560276395 | 2.237937794 | 0.025225112 | 0.168250668 |
| 3.38579066 | -2.237917632 | 0.025226427 | 0.168250668 |
| 0.335381382 | -2.237269523 | 0.02526873 | 0.16850517 |
| 0.230266443 | -2.237017228 | 0.025285214 | 0.168587444 |
| 3.385796296 | -2.236922858 | 0.025291382 | 0.168600922 |
| 0.152491599 | 2.236807348 | 0.025298934 | 0.168623617 |
| 0.62572092 | -2.236334537 | 0.025329866 | 0.168802111 |
| 0.182942142 | -2.235588952 | 0.025378709 | 0.169099893 |
| 0.062689335 | 2.235514436 | 0.025383595 | 0.169104736 |
| 0.118348623 | -2.235320258 | 0.025396331 | 0.169161865 |
| 3.385417942 | 2.235206872 | 0.025403771 | 0.169169292 |
| 0.077670604 | 2.235137744 | 0.025408307 | 0.169169292 |
| 0.183342682 | 2.235034974 | 0.025415053 | 0.169169292 |
| 0.344454317 | -2.23497542 | 0.025418962 | 0.169169292 |
| 0.317916 | 2.234925511 | 0.025422239 | 0.169169292 |
| 2.155270886 | -2.234922903 | 0.025422411 | 0.169169292 |
| 0.25014382 | 2.234634302 | 0.025441367 | 0.169234829 |
| 0.148111623 | 2.234584238 | 0.025444657 | 0.169234829 |
| 0.346698379 | -2.234582867 | 0.025444747 | 0.169234829 |
| 0.316874669 | -2.234298919 | 0.025463411 | 0.169313698 |
| 0.094427859 | 2.234275772 | 0.025464933 | 0.169313698 |
| 0.586172457 | -2.233834465 | 0.025493967 | 0.169479023 |
| 0.3769279 | 2.233555663 | 0.025512324 | 0.169550878 |
| 0.216381324 | -2.233543637 | 0.025513116 | 0.169550878 |
| 3.385428828 | 2.232936297 | 0.025553146 | 0.169767187 |

| | | | |
|---|---|---|---|
| 0.407078502 | -2.232923098 | 0.025554016 | 0.169767187 |
| 0.18127629 | 2.232842242 | 0.02555935 | 0.169770402 |
| 3.385429535 | 2.232789165 | 0.025562851 | 0.169770402 |
| 0.446120548 | -2.232385703 | 0.025589482 | 0.169919509 |
| 3.385431833 | 2.232311515 | 0.025594381 | 0.169924291 |
| 0.090954765 | 2.23220852 | 0.025601185 | 0.169941708 |
| 3.385433193 | 2.23202907 | 0.025613042 | 0.169992662 |
| 0.105816895 | 2.231959563 | 0.025617636 | 0.169995402 |
| 1.632999021 | 2.231730661 | 0.02563277 | 0.170068072 |
| 3.385435151 | 2.231622833 | 0.025639901 | 0.170068755 |
| 0.139531923 | 2.231602619 | 0.025641238 | 0.170068755 |
| 0.522813528 | -2.231160974 | 0.025670468 | 0.170226685 |
| 3.385437744 | 2.231085266 | 0.025675482 | 0.170226685 |
| 0.114577634 | 2.231053131 | 0.02567761 | 0.170226685 |
| 3.385830351 | -2.230960251 | 0.025683762 | 0.170239713 |
| 0.101576336 | -2.230870098 | 0.025689735 | 0.170251548 |
| 3.385832348 | -2.230613107 | 0.025706768 | 0.170336664 |
| 3.385833106 | -2.230481498 | 0.025715494 | 0.170338966 |
| 3.385833106 | -2.230481498 | 0.025715494 | 0.170338966 |
| 0.347659302 | 2.230272841 | 0.025729335 | 0.170402884 |
| 0.545895867 | -2.230204457 | 0.025733873 | 0.170403292 |
| 0.1506774 | 2.23014559 | 0.025737779 | 0.170403292 |
| 0.385648656 | -2.229856765 | 0.025756953 | 0.170502477 |
| 0.836660904 | 2.229299752 | 0.025793967 | 0.170676373 |
| 0.271024549 | 2.229293453 | 0.025794386 | 0.170676373 |
| 0.171446715 | 2.229257534 | 0.025796774 | 0.170676373 |
| 3.385840444 | -2.229208812 | 0.025800015 | 0.170676373 |
| 3.385447419 | 2.229085836 | 0.025808194 | 0.17070271 |
| 0.251830408 | 2.228571926 | 0.025842401 | 0.170878378 |
| 0.920740596 | -2.228347706 | 0.025857337 | 0.170878378 |
| 0.436888203 | 2.228181667 | 0.025868403 | 0.170878378 |
| 0.098523471 | -2.228166429 | 0.025869419 | 0.170878378 |
| 3.385846752 | -2.228117947 | 0.025872651 | 0.170878378 |
| 3.385846752 | -2.228117947 | 0.025872651 | 0.170878378 |
| 0.101813863 | 2.228109022 | 0.025873246 | 0.170878378 |
| 0.291653383 | -2.228066693 | 0.025876068 | 0.170878378 |
| 0.141912128 | -2.228011857 | 0.025879724 | 0.170878378 |
| 0.075250704 | 2.228007481 | 0.025880016 | 0.170878378 |
| 1.298904868 | -2.227992967 | 0.025880984 | 0.170878378 |
| 3.385848036 | -2.227896186 | 0.025887439 | 0.170893242 |
| 0.281096133 | -2.22777497 | 0.025895525 | 0.170918871 |
| 0.117176939 | 2.227609987 | 0.025906534 | 0.170944297 |
| 0.148945039 | -2.227533935 | 0.02591161 | 0.170944297 |
| 0.112991571 | 2.227466626 | 0.025916104 | 0.170944297 |
| 0.125513913 | 2.227465266 | 0.025916195 | 0.170944297 |

| | | | |
|---|---|---|---|
| 2.960055389 | 2.227021419 | 0.025945842 | 0.171112094 |
| 3.385854519 | -2.226778375 | 0.025962089 | 0.171191474 |
| 3.385854949 | -2.226704376 | 0.025967038 | 0.171196339 |
| 0.154850279 | 2.226558752 | 0.025976778 | 0.171232791 |
| 3.385857333 | -2.226294058 | 0.025994491 | 0.171321774 |
| 0.117572639 | 2.226050379 | 0.026010807 | 0.171401523 |
| 3.385462566 | 2.225974246 | 0.026015907 | 0.171407345 |
| 0.10826999 | 2.225677823 | 0.026035769 | 0.171510419 |
| 3.385465263 | 2.225422535 | 0.026052886 | 0.171595374 |
| 0.368842192 | -2.225006655 | 0.026080791 | 0.171751347 |
| 3.385470139 | 2.224426992 | 0.02611973 | 0.171979913 |
| 0.173775812 | 2.224073885 | 0.026143474 | 0.172088873 |
| 0.137474699 | 2.224055013 | 0.026144743 | 0.172088873 |
| 0.384698739 | -2.2237794 | 0.02616329 | 0.172183076 |
| 0.194605001 | 2.223393751 | 0.026189261 | 0.172305436 |
| 0.13190722 | 2.223377457 | 0.026190359 | 0.172305436 |
| 3.385875107 | -2.22324793 | 0.026199086 | 0.17233288 |
| 0.123597853 | 2.22318976 | 0.026203007 | 0.17233288 |
| 0.569895412 | -2.222815153 | 0.026228267 | 0.17247111 |
| 3.38547962 | 2.222497615 | 0.026249695 | 0.172532794 |
| 3.38547962 | 2.222497615 | 0.026249695 | 0.172532794 |
| 0.34255672 | -2.222487501 | 0.026250378 | 0.172532794 |
| 0.141034615 | 2.222392562 | 0.026256788 | 0.172547029 |
| 0.13728027 | -2.222127855 | 0.026274666 | 0.172636616 |
| 3.385483631 | 2.221684202 | 0.026304655 | 0.17280573 |
| 0.059533038 | -2.221511616 | 0.026316329 | 0.172854491 |
| 0.353058745 | 2.221319589 | 0.026329323 | 0.172901599 |
| 0.256678398 | -2.221240786 | 0.026334657 | 0.172901599 |
| 0.368714435 | 2.221217129 | 0.026336259 | 0.172901599 |
| 0.317332557 | -2.220942328 | 0.026354868 | 0.172995837 |
| 3.385488145 | 2.220770421 | 0.026366515 | 0.173044353 |
| 0.157442734 | 2.220590723 | 0.026378695 | 0.173096348 |
| 0.239550793 | -2.220325595 | 0.026396674 | 0.173186374 |
| 3.385492179 | 2.21995528 | 0.026421803 | 0.173318202 |
| 0.135522374 | -2.219903891 | 0.026425292 | 0.173318202 |
| 0.025212619 | 2.219687162 | 0.026440011 | 0.173386768 |
| 0.125100323 | -2.219463692 | 0.026455195 | 0.173443934 |
| 0.112573584 | 2.219433302 | 0.02645726 | 0.173443934 |
| 0.201895088 | -2.2191715 | 0.026475059 | 0.173532639 |
| 1.050732303 | 2.219071874 | 0.026481835 | 0.173549074 |
| 0.579273272 | 2.218958987 | 0.026489515 | 0.173552646 |
| 1.633319816 | 2.218938373 | 0.026490917 | 0.173552646 |
| 2.175053768 | -2.218727819 | 0.026505247 | 0.173595208 |
| 0.590896877 | -2.218717446 | 0.026505953 | 0.173595208 |
| 0.306899264 | -2.218576267 | 0.026515566 | 0.173610494 |

| | | | |
|---|---|---|---|
| 0.426606947 | 2.218557738 | 0.026516827 | 0.173610494 |
| 0.223799006 | 2.218135932 | 0.026545565 | 0.173750044 |
| 0.173857616 | -2.218043578 | 0.026551861 | 0.173750044 |
| 0.535161028 | -2.218013489 | 0.026553913 | 0.173750044 |
| 3.385906228 | -2.217965694 | 0.026557172 | 0.173750044 |
| 0.171108189 | -2.217868699 | 0.026563786 | 0.173750044 |
| 0.231448124 | 2.217854079 | 0.026564783 | 0.173750044 |
| 0.769187931 | 2.217721824 | 0.026573805 | 0.173750044 |
| 1.089104435 | 2.217696943 | 0.026575503 | 0.173750044 |
| 3.38590806 | -2.217656785 | 0.026578243 | 0.173750044 |
| 0.226131678 | -2.217618192 | 0.026580876 | 0.173750044 |
| 3.385504676 | 2.217440459 | 0.026593008 | 0.173787033 |
| 0.232836874 | 2.217380014 | 0.026597134 | 0.173787033 |
| 0.504970716 | 2.217347443 | 0.026599358 | 0.173787033 |
| 0.245544877 | -2.217281923 | 0.026603832 | 0.173788338 |
| 0.264989331 | -2.217207857 | 0.026608891 | 0.17379346 |
| 0.13222545 | 2.216899837 | 0.026629937 | 0.173895607 |
| 0.084736861 | -2.216822171 | 0.026635246 | 0.173895607 |
| 0.157737495 | -2.216791225 | 0.026637361 | 0.173895607 |
| 0.093599997 | -2.216535013 | 0.026654883 | 0.173982055 |
| 1.074649821 | 2.216438217 | 0.026661505 | 0.173997346 |
| 0.128453812 | 2.216242658 | 0.026674888 | 0.174035025 |
| 3.385916546 | -2.216228757 | 0.026675839 | 0.174035025 |
| 3.385917993 | -2.215985673 | 0.026692483 | 0.174115673 |
| 1.618414313 | 2.215695672 | 0.026712352 | 0.174217322 |
| 3.38592084 | -2.215507833 | 0.026725227 | 0.174273343 |
| 3.385516047 | 2.215164947 | 0.026748745 | 0.174389311 |
| 0.577558162 | -2.215123487 | 0.02675159 | 0.174389311 |
| 0.299804226 | -2.214841416 | 0.026770951 | 0.174487551 |
| 0.247600901 | -2.214601299 | 0.026787443 | 0.174567054 |
| 3.385927895 | -2.214326258 | 0.026806344 | 0.174657102 |
| 0.357126732 | -2.214164581 | 0.026817459 | 0.174657102 |
| 0.27518449 | -2.214122756 | 0.026820336 | 0.174657102 |
| 0.101018445 | -2.214098393 | 0.026822011 | 0.174657102 |
| 0.195911773 | 2.214041727 | 0.026825909 | 0.174657102 |
| 0.288281587 | 2.214025348 | 0.026827035 | 0.174657102 |
| 0.457830311 | -2.213318937 | 0.026875665 | 0.174924423 |
| 0.334365009 | -2.213303912 | 0.0268767 | 0.174924423 |
| 0.099084337 | 2.213140838 | 0.026887937 | 0.174969551 |
| 0.38737411 | 2.212523443 | 0.026930518 | 0.175218597 |
| 0.175549094 | -2.212343932 | 0.02694291 | 0.175271172 |
| 3.385940336 | -2.212250349 | 0.026949372 | 0.175285163 |
| 0.280246812 | 2.212133687 | 0.026957429 | 0.175298464 |
| 0.250239254 | -2.212070006 | 0.026961828 | 0.175298464 |
| 3.385941639 | -2.212033485 | 0.026964351 | 0.175298464 |

| | | | |
| --- | --- | --- | --- |
| 0.505873198 | 2.211909688 | 0.026972906 | 0.175326043 |
| 0.074552209 | 2.211596923 | 0.026994528 | 0.175422276 |
| 0.201465365 | 2.211570731 | 0.02699634 | 0.175422276 |
| 3.38553824 | 2.210758094 | 0.027052593 | 0.175755918 |
| 1.564731392 | -2.210704155 | 0.027056331 | 0.175755918 |
| 0.231609717 | 2.210002393 | 0.027104996 | 0.176043919 |
| 0.904564223 | -2.209838042 | 0.027116405 | 0.176089886 |
| 0.527943649 | 2.209669618 | 0.0271281 | 0.176137701 |
| 0.576097688 | -2.209323131 | 0.027152173 | 0.176265858 |
| 0.183505919 | 2.209123358 | 0.027166062 | 0.176327864 |
| 0.172076736 | 2.208816614 | 0.027187399 | 0.1764194 |
| 0.190339392 | -2.208760193 | 0.027191325 | 0.1764194 |
| 0.230093769 | -2.208680267 | 0.027196888 | 0.1764194 |
| 0.617859142 | 2.208618822 | 0.027201165 | 0.1764194 |
| 3.385962305 | -2.208608842 | 0.02720186 | 0.1764194 |
| 0.307150545 | 2.208242829 | 0.02722735 | 0.176556556 |
| 0.411983503 | 2.208133256 | 0.027234985 | 0.176577904 |
| 0.347313005 | -2.208047957 | 0.02724093 | 0.176588288 |
| 3.38596635 | -2.20794179 | 0.027248331 | 0.176589013 |
| 3.385966471 | -2.207921746 | 0.027249729 | 0.176589013 |
| 1.663100147 | -2.207853998 | 0.027254452 | 0.176591479 |
| 0.221186568 | -2.207718672 | 0.02726389 | 0.176624483 |
| 0.332053797 | -2.207072499 | 0.027308995 | 0.176846376 |
| 0.328831607 | -2.207072392 | 0.027309002 | 0.176846376 |
| 0.136047841 | 2.207041062 | 0.027311191 | 0.176846376 |
| 0.219638464 | 2.206807751 | 0.027327493 | 0.176913059 |
| 1.240487779 | -2.206769149 | 0.027330191 | 0.176913059 |
| 0.090170675 | -2.206532515 | 0.027346736 | 0.176991977 |
| 3.385975677 | -2.20640751 | 0.02735548 | 0.177003348 |
| 3.385560501 | 2.206382917 | 0.0273572 | 0.177003348 |
| 3.385561281 | 2.206230438 | 0.027367869 | 0.177044204 |
| 0.402897211 | -2.20591921 | 0.027389657 | 0.177135901 |
| 0.07385138 | 2.205903497 | 0.027390757 | 0.177135901 |
| 0.425041968 | -2.205748083 | 0.027401643 | 0.17715054 |
| 0.273713888 | -2.205746771 | 0.027401735 | 0.17715054 |
| 0.431681039 | 2.205578785 | 0.027413506 | 0.177186924 |
| 3.38556544 | 2.205418139 | 0.027424766 | 0.177186924 |
| 3.385982091 | -2.205355574 | 0.027429153 | 0.177186924 |
| 3.385982091 | -2.205355574 | 0.027429153 | 0.177186924 |
| 3.385982091 | -2.205355574 | 0.027429153 | 0.177186924 |
| 0.247757807 | -2.205169006 | 0.027442237 | 0.177209483 |
| 3.385566934 | 2.205126773 | 0.0274452 | 0.177209483 |
| 0.289458797 | -2.205119347 | 0.027445721 | 0.177209483 |
| 0.714467932 | 2.205023533 | 0.027452443 | 0.177224744 |
| 3.385568892 | 2.204745169 | 0.027471982 | 0.177320321 |

| | | | |
|---|---|---|---|
| 3.385569242 | 2.204676938 | 0.027476773 | 0.177320321 |
| 0.200997434 | 2.204626252 | 0.027480332 | 0.177320321 |
| 0.169905039 | -2.204559335 | 0.027485032 | 0.177322102 |
| 0.227849244 | -2.204498138 | 0.027489331 | 0.177322102 |
| 3.385988543 | -2.204299898 | 0.02750326 | 0.177383812 |
| 0.092846188 | 2.204167739 | 0.02751255 | 0.177415582 |
| 0.265140561 | -2.203911827 | 0.027530546 | 0.177503477 |
| 0.208495503 | 2.203635401 | 0.027549996 | 0.177596925 |
| 0.280567809 | -2.203581699 | 0.027553776 | 0.177596925 |
| 0.071295586 | 2.20340398 | 0.027566288 | 0.177649411 |
| 0.426572409 | -2.203170018 | 0.027582768 | 0.177727443 |
| 0.161116541 | -2.202645185 | 0.027619767 | 0.177937644 |
| 0.184292495 | -2.202560557 | 0.027625736 | 0.177947908 |
| 0.118813321 | 2.202416161 | 0.027635925 | 0.17798534 |
| 0.119177547 | -2.202238045 | 0.027648498 | 0.17803811 |
| 0.331377106 | 2.201785091 | 0.027680493 | 0.17821591 |
| 0.34553058 | -2.201679748 | 0.027687938 | 0.178235623 |
| 0.070848001 | 2.20147647 | 0.027702311 | 0.178285654 |
| 0.131664977 | -2.201445791 | 0.02770448 | 0.178285654 |
| 3.386006704 | -2.201342572 | 0.027711781 | 0.178304415 |
| 0.495936671 | -2.201251794 | 0.027718203 | 0.178317518 |
| 3.38601032 | -2.200756184 | 0.027753289 | 0.178488168 |
| 0.102002253 | -2.200730185 | 0.027755131 | 0.178488168 |
| 0.530292933 | 2.200661691 | 0.027759983 | 0.178488168 |
| 0.120549655 | 2.200629129 | 0.02776229 | 0.178488168 |
| 0.128754147 | 2.200564613 | 0.027766861 | 0.178489334 |
| 0.24631402 | -2.200425203 | 0.027776741 | 0.178499193 |
| 3.386012452 | -2.20041086 | 0.027777758 | 0.178499193 |
| 3.385591534 | 2.20035715 | 0.027781566 | 0.178499193 |
| 0.876316677 | 2.199668622 | 0.027830415 | 0.178765735 |
| 0.496448572 | -2.199515849 | 0.027841263 | 0.178765735 |
| 0.091285188 | 2.19951116 | 0.027841597 | 0.178765735 |
| 3.386018409 | -2.19944728 | 0.027846134 | 0.178765735 |
| 0.649933589 | -2.199413538 | 0.027848531 | 0.178765735 |
| 0.184936039 | 2.199390533 | 0.027850165 | 0.178765735 |
| 0.188869757 | -2.199338982 | 0.027853828 | 0.178765735 |
| 0.516889165 | -2.199264989 | 0.027859086 | 0.17877126 |
| 0.157313427 | -2.198918689 | 0.027883705 | 0.178877288 |
| 0.283670524 | 2.198908801 | 0.027884408 | 0.178877288 |
| 0.286456354 | -2.19865908 | 0.027902173 | 0.178899461 |
| 0.182362188 | -2.198602256 | 0.027906216 | 0.178899461 |
| 1.319302416 | -2.198591916 | 0.027906952 | 0.178899461 |
| 0.097602313 | 2.198590682 | 0.02790704 | 0.178899461 |
| 0.098761516 | 2.198550995 | 0.027909865 | 0.178899461 |
| 3.385602633 | 2.198222365 | 0.027933264 | 0.179010878 |

| | | | |
|---|---|---|---|
| 3.386026244 | -2.198183213 | 0.027936052 | 0.179010878 |
| 3.386026764 | -2.198099503 | 0.027942016 | 0.179020877 |
| 0.958052245 | 2.197922402 | 0.027954636 | 0.179073515 |
| 3.385605845 | 2.19760659 | 0.027977153 | 0.179189523 |
| 3.386031021 | -2.197414365 | 0.027990866 | 0.179249117 |
| 0.345534853 | 2.197335424 | 0.0279965 | 0.179256957 |
| 0.534694234 | 2.196792386 | 0.028035277 | 0.179457488 |
| 0.140050589 | -2.196732592 | 0.02803955 | 0.179457488 |
| 0.227463715 | -2.196668106 | 0.028044158 | 0.179457488 |
| 0.104049573 | -2.196649699 | 0.028045474 | 0.179457488 |
| 0.391011487 | 2.1964669 | 0.028058542 | 0.179512855 |
| 0.834644075 | 2.196358779 | 0.028066274 | 0.179533692 |
| 0.080443103 | -2.196292022 | 0.028071048 | 0.179533692 |
| 3.385613009 | 2.19623614 | 0.028075046 | 0.179533692 |
| 3.386041104 | -2.195796066 | 0.028106543 | 0.17970283 |
| 0.606726603 | 2.195743121 | 0.028110335 | 0.17970283 |
| 0.376364898 | -2.195076321 | 0.028158123 | 0.179980032 |
| 3.38604729 | -2.194806273 | 0.028177497 | 0.180006242 |
| 0.964756078 | 2.194757023 | 0.028181032 | 0.180006242 |
| 3.386047876 | -2.194712675 | 0.028184215 | 0.180006242 |
| 3.386048245 | -2.194653647 | 0.028188452 | 0.180006242 |
| 0.226254146 | -2.194652678 | 0.028188522 | 0.180006242 |
| 0.195059892 | -2.194618332 | 0.028190987 | 0.180006242 |
| 3.38562166 | 2.194587301 | 0.028193215 | 0.180006242 |
| 3.385623226 | 2.194289448 | 0.028214608 | 0.180114542 |
| 3.38605163 | -2.194113211 | 0.028227272 | 0.180141238 |
| 1.491762731 | -2.194107937 | 0.028227651 | 0.180141238 |
| 0.323449887 | 2.193594245 | 0.028264592 | 0.180323965 |
| 0.115090302 | -2.193586444 | 0.028265154 | 0.180323965 |
| 0.648623984 | 2.192927972 | 0.028312569 | 0.180598122 |
| 3.386061841 | -2.192486976 | 0.028344362 | 0.180772563 |
| 3.38606319 | -2.192272507 | 0.028359836 | 0.18084288 |
| 0.497556271 | -2.191811492 | 0.028393121 | 0.181026739 |
| 0.424242862 | -2.191585274 | 0.028409466 | 0.181102552 |
| 0.714269473 | 2.191369164 | 0.028425089 | 0.181173735 |
| 3.385642901 | 2.190565275 | 0.028483266 | 0.181516088 |
| 3.385645485 | 2.190078642 | 0.028518534 | 0.181705501 |
| 3.38564601 | 2.189979886 | 0.028525696 | 0.181705501 |
| 3.386078002 | -2.18992552 | 0.028529639 | 0.181705501 |
| 0.196836266 | 2.189908613 | 0.028530865 | 0.181705501 |
| 0.068538932 | -2.189501746 | 0.028560392 | 0.18186506 |
| 0.664768507 | -2.189085771 | 0.028590607 | 0.182028951 |
| 0.112958613 | 2.188859126 | 0.028607081 | 0.182086046 |
| 0.081153214 | 2.188839176 | 0.028608531 | 0.182086046 |
| 3.385653324 | 2.188605493 | 0.028625526 | 0.182140882 |

| | | | |
|---|---|---|---|
| 0.126206788 | 2.188570742 | 0.028628054 | 0.182140882 |
| 3.38565394 | 2.188490003 | 0.028633929 | 0.182140882 |
| 0.230045658 | -2.188465264 | 0.028635729 | 0.182140882 |
| 0.129174791 | 2.188398389 | 0.028640596 | 0.182140882 |
| 0.231151805 | -2.188351259 | 0.028644026 | 0.182140882 |
| 3.386088649 | -2.188246308 | 0.028651666 | 0.182160973 |
| 0.829149831 | -2.188058341 | 0.028665353 | 0.1822195 |
| 0.131183485 | 2.18770044 | 0.02869143 | 0.182356755 |
| 0.28958826 | -2.187495991 | 0.028706336 | 0.182422975 |
| 1.41190908 | 2.18714196 | 0.028732162 | 0.182558565 |
| 3.386096274 | -2.187047767 | 0.028739037 | 0.182573714 |
| 0.207971157 | 2.18679119 | 0.028757771 | 0.182663102 |
| 0.214433721 | -2.186732015 | 0.028762093 | 0.182663102 |
| 1.324468072 | -2.186584806 | 0.028772848 | 0.182702863 |
| 0.1522268 | 2.186468246 | 0.028781365 | 0.182728413 |
| 0.162521242 | 2.186391912 | 0.028786945 | 0.182735301 |
| 0.167049406 | -2.186294188 | 0.028794089 | 0.182752119 |
| 0.952401721 | -2.186226223 | 0.028799059 | 0.182755131 |
| 3.386103427 | -2.185926547 | 0.02882098 | 0.182842557 |
| 0.333347314 | 2.185914932 | 0.02882183 | 0.182842557 |
| 3.385668133 | 2.185836284 | 0.028827585 | 0.182850539 |
| 3.386109311 | -2.185006294 | 0.028888385 | 0.183207606 |
| 0.18453402 | -2.184762026 | 0.0289063 | 0.183280581 |
| 0.250131561 | 2.184726478 | 0.028908908 | 0.183280581 |
| 3.386111958 | -2.184593074 | 0.028918696 | 0.183314055 |
| 3.386113562 | -2.18434275 | 0.028937072 | 0.183401942 |
| 0.127336614 | 2.1841364 | 0.028952227 | 0.183469394 |
| 0.395637357 | 2.183841404 | 0.028973904 | 0.18357815 |
| 3.385679918 | 2.183645213 | 0.028988329 | 0.183583717 |
| 3.385679918 | 2.183645213 | 0.028988329 | 0.183583717 |
| 3.385679918 | 2.183645213 | 0.028988329 | 0.183583717 |
| 3.385681296 | 2.183389613 | 0.02900713 | 0.18365448 |
| 1.349770182 | 2.183370503 | 0.029008536 | 0.18365448 |
| 0.12838735 | 2.182992638 | 0.029036352 | 0.183801963 |
| 0.583325486 | -2.182664201 | 0.029060548 | 0.183916542 |
| 0.41997221 | 2.182624148 | 0.0290635 | 0.183916542 |
| 0.316664877 | 2.182508892 | 0.029071996 | 0.183941675 |
| 0.395629654 | -2.18233207 | 0.029085034 | 0.183995535 |
| 0.233794614 | -2.182249549 | 0.02909112 | 0.184005409 |
| 0.288507607 | -2.182098551 | 0.02910226 | 0.184047238 |
| 0.256632465 | -2.181728117 | 0.029129605 | 0.184176163 |
| 0.178840812 | -2.181669247 | 0.029133952 | 0.184176163 |
| 0.56856 | -2.181638326 | 0.029136236 | 0.184176163 |
| 0.151495182 | 2.181551087 | 0.02914268 | 0.184188262 |
| 0.448294623 | 2.180946319 | 0.029187387 | 0.184442149 |

| | | | |
|---|---|---|---|
| 3.385695884 | 2.180694414 | 0.029206026 | 0.184531255 |
| 0.256629197 | -2.180552871 | 0.029216504 | 0.184568774 |
| 3.38613934 | -2.180340621 | 0.029232222 | 0.184614184 |
| 0.770968152 | -2.180333174 | 0.029232774 | 0.184614184 |
| 0.217506874 | -2.180037919 | 0.029254651 | 0.184723652 |
| 0.182477362 | -2.1798033 | 0.029272045 | 0.184804785 |
| 0.337747519 | -2.179102536 | 0.029324052 | 0.185104379 |
| 3.386148321 | -2.178955057 | 0.029335007 | 0.185136358 |
| 3.386148602 | -2.178911745 | 0.029338225 | 0.185136358 |
| 0.235912673 | -2.178832036 | 0.029344148 | 0.185144999 |
| 0.262398543 | -2.178624894 | 0.029359545 | 0.185213405 |
| 0.517348865 | 2.178460193 | 0.029371793 | 0.185233376 |
| 3.386151538 | -2.178459787 | 0.029371823 | 0.185233376 |
| 0.088478665 | -2.17826754 | 0.029386124 | 0.18527423 |
| 0.39136547 | -2.178250198 | 0.029387415 | 0.18527423 |
| 0.263897786 | 2.177852829 | 0.029416995 | 0.185431968 |
| 0.377992286 | -2.177625843 | 0.029433904 | 0.185509792 |
| 0.452647618 | -2.177430129 | 0.02944849 | 0.185525109 |
| 0.452647618 | -2.177430129 | 0.02944849 | 0.185525109 |
| 0.354289193 | 2.177409554 | 0.029450023 | 0.185525109 |
| 0.560855311 | 2.177314934 | 0.029457078 | 0.185538132 |
| 0.153901419 | 2.177259415 | 0.029461217 | 0.185538132 |
| 3.38571548 | 2.177100469 | 0.029473072 | 0.185584043 |
| 3.386160887 | -2.177023792 | 0.029478792 | 0.185591319 |
| 0.345596246 | 2.176502855 | 0.02951768 | 0.185807377 |
| 3.386166914 | -2.176100515 | 0.029547745 | 0.185967838 |
| 0.368339012 | -2.175755809 | 0.029573525 | 0.186101279 |
| 3.385724344 | 2.175484669 | 0.029593816 | 0.186197853 |
| 3.385724653 | 2.175428369 | 0.029598031 | 0.186197853 |
| 0.11264212 | 2.175231896 | 0.029612743 | 0.18625396 |
| 0.2470207 | 2.175137534 | 0.029619812 | 0.18625396 |
| 0.218936197 | 2.175125778 | 0.029620692 | 0.18625396 |
| 3.386175272 | -2.174823549 | 0.029643342 | 0.186367556 |
| 0.155757162 | -2.174607799 | 0.029659519 | 0.186415306 |
| 0.428523174 | 2.174599971 | 0.029660107 | 0.186415306 |
| 3.38573135 | 2.17421174 | 0.029689237 | 0.186569552 |
| 0.980973819 | 2.174113383 | 0.029696621 | 0.186587115 |
| 0.116544079 | -2.17388472 | 0.029713794 | 0.186643503 |
| 0.408182683 | 2.173871635 | 0.029714777 | 0.186643503 |
| 0.378052963 | -2.173442125 | 0.029747057 | 0.186817401 |
| 0.485697841 | -2.173286577 | 0.029758755 | 0.186862003 |
| 3.386186513 | -2.173112137 | 0.029771878 | 0.186915539 |
| 0.386003507 | -2.17299722 | 0.029780527 | 0.186940968 |
| 0.211522284 | -2.172770676 | 0.029797581 | 0.186965846 |
| 0.261187871 | -2.172738431 | 0.02980001 | 0.186965846 |

| | | | |
|---|---|---|---|
| 0.166937926 | -2.172713085 | 0.029801918 | 0.186965846 |
| 0.259539172 | 2.172656423 | 0.029806186 | 0.186965846 |
| 0.39211049 | -2.172639211 | 0.029807482 | 0.186965846 |
| 0.177760343 | -2.172519504 | 0.0298165 | 0.186980253 |
| 0.08179962 | 2.172486633 | 0.029818977 | 0.186980253 |
| 0.359031294 | 2.171938902 | 0.029860272 | 0.18721032 |
| 0.152545819 | -2.171603522 | 0.029885581 | 0.187336087 |
| 0.344209315 | -2.171550994 | 0.029889547 | 0.187336087 |
| 0.117090271 | -2.171466934 | 0.029895894 | 0.187340846 |
| 0.151254199 | -2.171418899 | 0.029899522 | 0.187340846 |
| 0.089840212 | -2.171057776 | 0.029926805 | 0.187482904 |
| 0.199104944 | -2.17071729 | 0.029952549 | 0.187596079 |
| 0.242527321 | 2.170696806 | 0.029954099 | 0.187596079 |
| 0.255346295 | 2.17054488 | 0.029965593 | 0.18763916 |
| 1.009864266 | -2.170307789 | 0.029983537 | 0.187717237 |
| 0.199203757 | 2.170258146 | 0.029987295 | 0.187717237 |
| 0.353488113 | -2.170061816 | 0.030002163 | 0.187781398 |
| 0.148228679 | 2.169720584 | 0.03002802 | 0.187914303 |
| 0.192655617 | 2.169633912 | 0.03003459 | 0.187926496 |
| 0.473155593 | 2.169493797 | 0.030045215 | 0.187964047 |
| 0.422217163 | -2.169146429 | 0.030071569 | 0.188095355 |
| 3.386213072 | -2.169095209 | 0.030075456 | 0.188095355 |
| 0.902223815 | -2.168870057 | 0.030092551 | 0.188173319 |
| 0.204247066 | 2.168731894 | 0.030103045 | 0.188209993 |
| 0.39759638 | 2.168424667 | 0.030126391 | 0.188326997 |
| 0.128953677 | 2.168335361 | 0.03013318 | 0.188340481 |
| 0.205632571 | 2.168033798 | 0.030156115 | 0.188416299 |
| 0.272655951 | -2.168009224 | 0.030157985 | 0.188416299 |
| 0.211056931 | 2.167977902 | 0.030160368 | 0.188416299 |
| 3.386220809 | -2.16793218 | 0.030163847 | 0.188416299 |
| 1.157356264 | -2.167522782 | 0.030195014 | 0.188564691 |
| 3.3862237 | -2.167498304 | 0.030196879 | 0.188564691 |
| 0.118738821 | 2.167332982 | 0.030209473 | 0.188614369 |
| 3.38577036 | 2.167192715 | 0.030220163 | 0.188652138 |
| 0.23959189 | 2.167096704 | 0.030227481 | 0.188668856 |
| 0.090371828 | -2.166828044 | 0.030247968 | 0.188748285 |
| 1.025106985 | -2.166808076 | 0.030249491 | 0.188748285 |
| 0.199257524 | 2.16626406 | 0.030291014 | 0.188977026 |
| 0.276479467 | 2.166179366 | 0.030297483 | 0.188977026 |
| 0.186926918 | 2.166145185 | 0.030300094 | 0.188977026 |
| 3.385779856 | 2.165501225 | 0.030349322 | 0.18919669 |
| 3.386237437 | -2.165443051 | 0.030353772 | 0.18919669 |
| 0.401564723 | -2.165407901 | 0.030356462 | 0.18919669 |
| 0.201395475 | -2.165304555 | 0.03036437 | 0.18919669 |
| 0.773004221 | -2.165262662 | 0.030367576 | 0.18919669 |

| | | | |
|---|---|---|---|
| 3.386238673 | -2.165258583 | 0.030367888 | 0.18919669 |
| 3.386238673 | -2.165258583 | 0.030367888 | 0.18919669 |
| 0.163653326 | 2.165164181 | 0.030375114 | 0.189212716 |
| 3.386240957 | -2.164917953 | 0.030393969 | 0.189301164 |
| 0.237445704 | -2.164731348 | 0.030408265 | 0.189351266 |
| 3.385784416 | 2.164691378 | 0.030411328 | 0.189351266 |
| 0.734653664 | -2.164606736 | 0.030417815 | 0.189352262 |
| 0.087410997 | -2.16456776 | 0.030420802 | 0.189352262 |
| 0.186088277 | -2.164475715 | 0.030427858 | 0.189367192 |
| 0.132550629 | -2.164340673 | 0.030438213 | 0.189402645 |
| 0.173046733 | -2.164108934 | 0.03045599 | 0.189471878 |
| 0.13942083 | 2.164074139 | 0.03045866 | 0.189471878 |
| 0.573324943 | 2.163870259 | 0.030474308 | 0.189519653 |
| 3.386248758 | -2.163756597 | 0.030483035 | 0.189519653 |
| 0.17575783 | 2.163745239 | 0.030483907 | 0.189519653 |
| 3.386249211 | -2.16368923 | 0.030488208 | 0.189519653 |
| 3.386249337 | -2.163670501 | 0.030489647 | 0.189519653 |
| 0.270102643 | 2.163456997 | 0.030506048 | 0.189592616 |
| 0.297034315 | -2.163354382 | 0.030513933 | 0.18961264 |
| 0.227402128 | -2.163177995 | 0.030527492 | 0.189667905 |
| 0.5812436 | -2.163005772 | 0.030540736 | 0.189697179 |
| 0.320987687 | 2.162995378 | 0.030541535 | 0.189697179 |
| 0.232181287 | -2.162851328 | 0.030552616 | 0.189737021 |
| 3.386256056 | -2.162672855 | 0.03056635 | 0.189793322 |
| 0.140769238 | 2.162610271 | 0.030571168 | 0.189794249 |
| 0.533359762 | -2.162431043 | 0.030584967 | 0.189850929 |
| 3.38579762 | 2.162355046 | 0.03059082 | 0.189858274 |
| 0.122760524 | -2.162199282 | 0.030602819 | 0.189878675 |
| 3.385799135 | 2.162087747 | 0.030611413 | 0.189878675 |
| 3.385799135 | 2.162087747 | 0.030611413 | 0.189878675 |
| 0.272494455 | 2.162018809 | 0.030616726 | 0.189878675 |
| 0.472914815 | -2.161979565 | 0.030619751 | 0.189878675 |
| 1.380356541 | 2.161948736 | 0.030622128 | 0.189878675 |
| 0.090927591 | 2.161880718 | 0.030627372 | 0.189882232 |
| 0.085458083 | -2.161755846 | 0.030637 | 0.189887786 |
| 3.386262736 | -2.161683367 | 0.030642591 | 0.189887786 |
| 0.753930602 | -2.161665603 | 0.030643961 | 0.189887786 |
| 0.875970262 | 2.161626864 | 0.030646949 | 0.189887786 |
| 3.386267473 | -2.160983008 | 0.030696652 | 0.190159246 |
| 0.270196927 | 2.160938177 | 0.030700115 | 0.190159246 |
| 0.872019137 | 2.160679168 | 0.030720131 | 0.190242777 |
| 0.471257615 | -2.160642586 | 0.030722959 | 0.190242777 |
| 0.139893934 | 2.160571325 | 0.030728468 | 0.190247917 |
| 0.140951921 | 2.160213913 | 0.030756114 | 0.190390083 |
| 0.871399075 | 2.160076389 | 0.030766756 | 0.190426973 |

| | | | |
|---|---|---|---|
| 0.120511209 | 2.159779104 | 0.030789774 | 0.190540431 |
| 0.16574071 | 2.159607804 | 0.030803044 | 0.190580799 |
| 0.24868139 | 2.159573883 | 0.030805672 | 0.190580799 |
| 0.213407445 | 2.159250234 | 0.030830759 | 0.190706982 |
| 0.25626692 | 2.159062158 | 0.030845345 | 0.190738791 |
| 0.073902225 | 2.159042752 | 0.03084685 | 0.190738791 |
| 0.273270624 | -2.158926409 | 0.030855877 | 0.190738791 |
| 3.386281729 | -2.158882326 | 0.030859297 | 0.190738791 |
| 0.253427691 | 2.158881548 | 0.030859358 | 0.190738791 |
| 0.162550995 | 2.15861661 | 0.030879923 | 0.190836892 |
| 0.578711763 | 2.158426556 | 0.030894683 | 0.190892505 |
| 3.385820251 | 2.158379836 | 0.030898312 | 0.190892505 |
| 0.220892906 | -2.157190985 | 0.030990787 | 0.191434731 |
| 0.406958526 | 2.157056181 | 0.031001287 | 0.191459683 |
| 0.757266086 | -2.15701823 | 0.031004244 | 0.191459683 |
| 0.151018828 | -2.15694286 | 0.031010117 | 0.191466869 |
| 0.134898379 | 2.156821746 | 0.031019556 | 0.191496069 |
| 3.385832442 | 2.156253656 | 0.031063864 | 0.191740486 |
| 0.149039283 | 2.155750264 | 0.031103171 | 0.191953966 |
| 1.236023635 | 2.155510356 | 0.031121919 | 0.19204052 |
| 3.386308322 | -2.154990926 | 0.031162544 | 0.192262022 |
| 3.386308983 | -2.154894544 | 0.031170087 | 0.192279383 |
| 0.218460653 | 2.154780953 | 0.031178979 | 0.192305059 |
| 3.386310497 | -2.154674209 | 0.031187337 | 0.192327433 |
| 0.357490997 | -2.154345636 | 0.031213076 | 0.19245697 |
| 0.269342837 | -2.15426657 | 0.031219273 | 0.192465989 |
| 0.19879756 | -2.154084092 | 0.031233578 | 0.192524986 |
| 0.656373154 | 2.154021739 | 0.031238467 | 0.192525935 |
| 3.386316875 | -2.153746736 | 0.031260039 | 0.192616843 |
| 0.585351291 | -2.153702961 | 0.031263474 | 0.192616843 |
| 0.095173032 | -2.15365255 | 0.03126743 | 0.192616843 |
| 0.671354661 | -2.153510442 | 0.031278584 | 0.192656368 |
| 0.175153035 | -2.153281855 | 0.031296534 | 0.192737728 |
| 3.386321211 | -2.153117399 | 0.031309453 | 0.192788088 |
| 0.554418838 | -2.152644872 | 0.031346599 | 0.192987587 |
| 0.145994585 | 2.152462287 | 0.031360962 | 0.193046785 |
| 3.38585476 | 2.152388275 | 0.031366786 | 0.193053406 |
| 0.372842727 | -2.152322391 | 0.031371972 | 0.193056095 |
| 3.386328262 | -2.15209588 | 0.031389804 | 0.193108328 |
| 0.301594136 | -2.152061864 | 0.031392482 | 0.193108328 |
| 0.108373422 | 2.151983929 | 0.03139862 | 0.193108328 |
| 0.243728234 | 2.15193239 | 0.03140268 | 0.193108328 |
| 0.222306781 | 2.151912997 | 0.031404207 | 0.193108328 |
| 0.488402163 | -2.151692785 | 0.031421559 | 0.19317863 |
| 0.169778458 | 2.151558077 | 0.031432177 | 0.19317863 |

| | | | |
|---|---|---|---|
| 3.385859762 | 2.151526766 | 0.031434646 | 0.19317863 |
| 3.385859762 | 2.151526766 | 0.031434646 | 0.19317863 |
| 0.207816714 | -2.151329269 | 0.03145022 | 0.19323203 |
| 3.386334017 | -2.151264005 | 0.031455368 | 0.19323203 |
| 0.162054452 | 2.151227559 | 0.031458243 | 0.19323203 |
| 0.241698221 | -2.151175559 | 0.031462345 | 0.19323203 |
| 0.261308589 | 2.150902024 | 0.031483934 | 0.193330272 |
| 0.11046708 | 2.150852402 | 0.031487851 | 0.193330272 |
| 3.385866372 | 2.150390959 | 0.031524303 | 0.193501466 |
| 0.473129026 | 2.150378947 | 0.031525252 | 0.193501466 |
| 3.386340777 | -2.150288924 | 0.031532368 | 0.193515927 |
| 0.272056591 | 2.150210302 | 0.031538584 | 0.193524862 |
| 0.102378205 | -2.149812287 | 0.031570066 | 0.193688809 |
| 0.138669264 | 2.149449491 | 0.031598786 | 0.193835763 |
| 1.488697403 | -2.149283376 | 0.031611943 | 0.193887223 |
| 0.374819271 | -2.149188938 | 0.031619426 | 0.193903863 |
| 3.385874212 | 2.149047553 | 0.031630631 | 0.193943324 |
| 0.384083188 | -2.148679205 | 0.031659838 | 0.194076623 |
| 0.273789944 | 2.148652993 | 0.031661918 | 0.194076623 |
| 0.082790638 | -2.148479786 | 0.031675661 | 0.194131596 |
| 0.487997466 | -2.148164204 | 0.031700713 | 0.194255855 |
| 0.50550676 | -2.147500482 | 0.031753459 | 0.194549748 |
| 0.078979819 | -2.147111055 | 0.031784441 | 0.194710233 |
| 0.149485119 | -2.146894657 | 0.031801669 | 0.194757329 |
| 3.385886831 | 2.146894149 | 0.03180171 | 0.194757329 |
| 0.952690205 | -2.146687619 | 0.031818159 | 0.194826522 |
| 3.385888372 | 2.146631982 | 0.031822592 | 0.194826522 |
| 0.332161151 | -2.146438654 | 0.031837998 | 0.194891498 |
| 3.385890107 | 2.146336874 | 0.031846112 | 0.194911818 |
| 3.386370205 | -2.146069543 | 0.031867431 | 0.195012944 |
| 3.386371881 | -2.145830546 | 0.031886501 | 0.195100277 |
| 0.213931104 | -2.145639954 | 0.031901715 | 0.195163999 |
| 0.465523973 | 2.145474187 | 0.031914953 | 0.195215611 |
| 0.127854303 | -2.144811846 | 0.031967894 | 0.195510021 |
| 3.385900206 | 2.144623444 | 0.031982966 | 0.195543375 |
| 3.385900206 | 2.144623444 | 0.031982966 | 0.195543375 |
| 3.386382826 | -2.144272543 | 0.032011055 | 0.195685685 |
| 0.204361631 | 2.144181002 | 0.032018387 | 0.195701077 |
| 0.084786999 | 2.143730351 | 0.032054499 | 0.195864621 |
| 0.427169085 | 2.143684855 | 0.032058147 | 0.195864621 |
| 0.133697451 | -2.143486574 | 0.032074048 | 0.195864621 |
| 0.133697451 | -2.143486574 | 0.032074048 | 0.195864621 |
| 0.133697451 | -2.143486574 | 0.032074048 | 0.195864621 |
| 0.133697451 | -2.143486574 | 0.032074048 | 0.195864621 |
| 2.443251142 | -2.143177622 | 0.032098838 | 0.195951317 |

| | | | |
|---|---|---|---|
| 0.377673424 | -2.143148683 | 0.032101161 | 0.195951317 |
| 0.145489465 | -2.143129471 | 0.032102704 | 0.195951317 |
| 3.386391463 | -2.143047127 | 0.032109314 | 0.195962249 |
| 0.611733177 | 2.142520644 | 0.032151609 | 0.196190925 |
| 0.960618924 | -2.142337331 | 0.032166347 | 0.196241988 |
| 3.386396766 | -2.142296493 | 0.032169631 | 0.196241988 |
| 0.786956917 | 2.14206071 | 0.032188597 | 0.196314502 |
| 1.727461902 | 2.142028674 | 0.032191175 | 0.196314502 |
| 0.625690008 | 2.141874642 | 0.032203571 | 0.19634065 |
| 1.677544352 | 2.14185539 | 0.032205121 | 0.19634065 |
| 3.386402289 | -2.141516122 | 0.03223244 | 0.196450551 |
| 0.341491036 | -2.141511514 | 0.032232811 | 0.196450551 |
| 0.114405772 | -2.140822524 | 0.032288353 | 0.19675957 |
| 0.147819705 | 2.14072317 | 0.032296369 | 0.196778925 |
| 0.072340012 | 2.140569055 | 0.032308807 | 0.19681888 |
| 3.386409339 | -2.140521959 | 0.032312608 | 0.19681888 |
| 3.386410163 | -2.140405961 | 0.032321973 | 0.196846433 |
| 0.2478232 | 2.140240652 | 0.032335323 | 0.196878422 |
| 0.168093065 | -2.140221005 | 0.03233691 | 0.196878422 |
| 0.168093065 | -2.140221005 | 0.03233691 | 0.196878422 |
| 1.355001472 | -2.140078733 | 0.032348405 | 0.196918915 |
| 1.232921023 | 2.13975534 | 0.032374544 | 0.197048536 |
| 0.706995505 | -2.139336502 | 0.032408425 | 0.197198621 |
| 3.385931995 | 2.139274268 | 0.032413462 | 0.197198621 |
| 0.36882565 | 2.139270673 | 0.032413753 | 0.197198621 |
| 0.16353253 | -2.139064769 | 0.032430423 | 0.197270519 |
| 0.129199752 | 2.138947965 | 0.032439883 | 0.197298542 |
| 3.385934923 | 2.138784935 | 0.03245309 | 0.197349348 |
| 0.537843537 | -2.138392402 | 0.032484909 | 0.197513297 |
| 3.385939001 | 2.138104337 | 0.032508276 | 0.19762582 |
| 0.196443719 | -2.138038147 | 0.032513647 | 0.197628924 |
| 0.274155177 | -2.137968561 | 0.032519295 | 0.197633706 |
| 0.212922078 | 2.137861011 | 0.032528025 | 0.19765722 |
| 0.30910842 | -2.137742807 | 0.032537623 | 0.197685996 |
| 0.38622176 | 2.137545742 | 0.032553629 | 0.197753693 |
| 0.366279559 | -2.137301745 | 0.032573457 | 0.19784458 |
| 0.141148069 | 2.136733191 | 0.032619699 | 0.19809585 |
| 0.488685035 | -2.136486594 | 0.032639773 | 0.198188153 |
| 3.386440584 | -2.13614364 | 0.032667708 | 0.198320982 |
| 0.464321066 | -2.136097304 | 0.032671483 | 0.198320982 |
| 0.679319299 | 2.136038429 | 0.032676282 | 0.198320982 |
| 3.386443216 | -2.135776833 | 0.032697608 | 0.19841145 |
| 3.38644394 | -2.135676054 | 0.032705828 | 0.19841145 |
| 3.38644394 | -2.135676054 | 0.032705828 | 0.19841145 |
| 0.225605559 | -2.135156609 | 0.03274822 | 0.198638986 |

| | | | |
|---|---|---|---|
| 0.363150626 | 2.134988646 | 0.032761938 | 0.19869255 |
| 0.256840764 | 2.13486437 | 0.03277209 | 0.198724482 |
| 0.602207984 | -2.134760861 | 0.032780549 | 0.198734953 |
| 0.061271685 | 2.134723611 | 0.032783593 | 0.198734953 |
| 3.386452536 | -2.134480607 | 0.032803459 | 0.198746144 |
| 0.3547849 | 2.134454141 | 0.032805624 | 0.198746144 |
| 0.084125248 | -2.13437975 | 0.032811708 | 0.198746144 |
| 0.122576965 | -2.134364237 | 0.032812977 | 0.198746144 |
| 0.567614585 | -2.134352132 | 0.032813967 | 0.198746144 |
| 0.241478114 | 2.13434233 | 0.032814769 | 0.198746144 |
| 0.235173918 | 2.134270722 | 0.032820626 | 0.198752015 |
| 0.141987249 | 2.134024983 | 0.032840736 | 0.198844175 |
| 0.218030489 | 2.13391316 | 0.03284989 | 0.198869986 |
| 0.395510454 | 2.133615955 | 0.032874231 | 0.198986924 |
| 0.995571018 | 2.133557813 | 0.032878994 | 0.198986924 |
| 0.59617189 | -2.133163986 | 0.032911276 | 0.199152653 |
| 0.174378851 | 2.132543325 | 0.032962207 | 0.199431161 |
| 0.412565011 | 2.132294488 | 0.032982645 | 0.199523858 |
| 0.615890009 | -2.132237313 | 0.032987343 | 0.199523858 |
| 3.386470006 | -2.132061231 | 0.033001813 | 0.199581693 |
| 3.385976095 | 2.131962414 | 0.033009937 | 0.19960113 |
| 3.386471995 | -2.131786535 | 0.033024399 | 0.199640864 |
| 0.226949375 | 2.131763079 | 0.033026328 | 0.199640864 |
| 0.101494458 | 2.131692662 | 0.03303212 | 0.199646195 |
| 3.385978207 | 2.13161529 | 0.033038486 | 0.199654987 |
| 3.38647463 | -2.131423075 | 0.033054304 | 0.199702012 |
| 0.54062271 | -2.131401361 | 0.033056091 | 0.199702012 |
| 0.17622635 | -2.131289187 | 0.033065325 | 0.199728123 |
| 0.092596716 | 2.131203434 | 0.033072386 | 0.199741099 |
| 0.182342711 | -2.1310357 | 0.033086201 | 0.199785467 |
| 3.386477736 | -2.130994927 | 0.03308956 | 0.199785467 |
| 0.201360097 | 2.130826345 | 0.033103451 | 0.199836693 |
| 0.199420448 | -2.13074743 | 0.033109955 | 0.199836693 |
| 0.328972634 | -2.130713047 | 0.03311279 | 0.199836693 |
| 3.385984389 | 2.130601037 | 0.033122024 | 0.19984442 |
| 0.077481297 | -2.13057828 | 0.033123901 | 0.19984442 |
| 3.38598551 | 2.130417399 | 0.033137169 | 0.199894808 |
| 3.386482989 | -2.130271991 | 0.033149165 | 0.199937507 |
| 3.385986958 | 2.13018018 | 0.033156741 | 0.19995354 |
| 0.189285611 | 2.12996417 | 0.033174572 | 0.200026089 |
| 0.483657967 | 2.129915254 | 0.033178611 | 0.200026089 |
| 0.084179799 | -2.1298028 | 0.033187897 | 0.200041553 |
| 0.578548212 | 2.129765048 | 0.033191016 | 0.200041553 |
| 0.606969755 | 2.129116177 | 0.03324465 | 0.200331607 |
| 0.300009406 | -2.129027248 | 0.033252006 | 0.200331607 |

| | | | |
|---|---|---|---|
| 0.069875852 | -2.129004073 | 0.033253923 | 0.200331607 |
| 0.233125792 | -2.128884427 | 0.033263824 | 0.200332769 |
| 0.46143414 | -2.128853607 | 0.033266374 | 0.200332769 |
| 0.358409504 | 2.128823111 | 0.033268898 | 0.200332769 |
| 0.40474114 | -2.128418927 | 0.033302365 | 0.2005046 |
| 0.095526566 | 2.128138116 | 0.033325634 | 0.200614987 |
| 0.2214533 | -2.127794077 | 0.033354161 | 0.20075699 |
| 0.39458269 | 2.12739589 | 0.033387203 | 0.200926127 |
| 3.386004638 | 2.127295336 | 0.033395552 | 0.200946626 |
| 0.509961211 | -2.126787066 | 0.033437779 | 0.201136766 |
| 0.33369408 | 2.126674195 | 0.033447163 | 0.201136766 |
| 0.131558736 | -2.126663228 | 0.033448075 | 0.201136766 |
| 3.386009032 | 2.126581362 | 0.033454882 | 0.201136766 |
| 0.721507202 | -2.126541554 | 0.033458193 | 0.201136766 |
| 3.386510549 | -2.126498417 | 0.033461781 | 0.201136766 |
| 3.386510549 | -2.126498417 | 0.033461781 | 0.201136766 |
| 0.383316748 | 2.126266864 | 0.033481045 | 0.201222815 |
| 3.3860115 | 2.126180906 | 0.033488199 | 0.201229702 |
| 0.50746875 | -2.126128883 | 0.03349253 | 0.201229702 |
| 0.413305356 | -2.12607471 | 0.033497039 | 0.201229702 |
| 0.308723549 | 2.125887318 | 0.033512643 | 0.201293698 |
| 3.386014289 | 2.125728784 | 0.033525849 | 0.201343273 |
| 3.386015045 | 2.125606275 | 0.033536057 | 0.201374833 |
| 0.663188758 | -2.125546423 | 0.033541045 | 0.201375044 |
| 0.247142226 | 2.12503539 | 0.03358366 | 0.20158522 |
| 0.630446505 | -2.125007731 | 0.033585968 | 0.20158522 |
| 0.107807101 | 2.12486206 | 0.033598125 | 0.201628421 |
| 0.54663382 | -2.124612869 | 0.033618929 | 0.201723498 |
| 0.289876643 | 2.124442917 | 0.033633124 | 0.201756409 |
| 0.207233679 | 2.124428384 | 0.033634339 | 0.201756409 |
| 0.364439765 | 2.124126457 | 0.033659571 | 0.20187798 |
| 0.231337471 | -2.124059817 | 0.033665142 | 0.201881614 |
| 0.134829774 | -2.123526402 | 0.033709766 | 0.202119399 |
| 3.386533879 | -2.123329747 | 0.03372623 | 0.202188299 |
| 0.162743559 | -2.122914905 | 0.033760983 | 0.202332463 |
| 0.207536633 | -2.122871898 | 0.033764588 | 0.202332463 |
| 0.078008301 | 2.122834339 | 0.033767736 | 0.202332463 |
| 1.761355297 | 2.122805153 | 0.033770183 | 0.202332463 |
| 3.386033439 | 2.122637136 | 0.033784271 | 0.202387045 |
| 0.240012041 | -2.122567961 | 0.033790072 | 0.202391979 |
| 0.313749734 | -2.122408824 | 0.033803422 | 0.202442116 |
| 1.653737979 | -2.122093057 | 0.033829924 | 0.202570996 |
| 0.378764923 | -2.121921994 | 0.033844289 | 0.202610302 |
| 1.83558342 | -2.121896206 | 0.033846455 | 0.202610302 |
| 0.577433794 | -2.121748621 | 0.033858853 | 0.202654682 |

| | | | |
|---|---|---|---|
| 0.208419571 | -2.121368028 | 0.033890844 | 0.202816297 |
| 0.786399437 | 2.121017524 | 0.033920328 | 0.202962868 |
| 3.386044325 | 2.120889476 | 0.033931104 | 0.202997476 |
| 0.159155903 | -2.120261265 | 0.033984018 | 0.203274826 |
| 0.221262655 | -2.120169751 | 0.033991732 | 0.203274826 |
| 0.077516408 | -2.120161089 | 0.033992463 | 0.203274826 |
| 0.215584979 | 2.11980376 | 0.034022598 | 0.203425117 |
| 0.138867058 | -2.119540356 | 0.034044827 | 0.203528095 |
| 0.512587916 | -2.119385967 | 0.034057862 | 0.203576087 |
| 0.915664911 | -2.118632995 | 0.034121495 | 0.203866662 |
| 0.499748172 | 2.118626704 | 0.034122027 | 0.203866662 |
| 0.495038547 | -2.118613238 | 0.034123166 | 0.203866662 |
| 3.38605882 | 2.118573455 | 0.034126531 | 0.203866662 |
| 3.386059265 | 2.118502601 | 0.034132525 | 0.203867093 |
| 0.256538933 | 2.118454061 | 0.034136632 | 0.203867093 |
| 3.386571535 | -2.11826414 | 0.034152704 | 0.203929691 |
| 0.329381415 | 2.118211674 | 0.034157145 | 0.203929691 |
| 0.232411965 | -2.118063894 | 0.034169657 | 0.20397444 |
| 3.386065448 | 2.117518586 | 0.03421586 | 0.204210883 |
| 0.098198688 | 2.117468327 | 0.034220121 | 0.204210883 |
| 0.289272181 | 2.11741864 | 0.034224334 | 0.204210883 |
| 3.386073929 | 2.116172488 | 0.03433014 | 0.204812155 |
| 0.131894717 | -2.115832425 | 0.034359062 | 0.20490066 |
| 3.386589861 | -2.115820299 | 0.034360094 | 0.20490066 |
| 3.386589861 | -2.115820299 | 0.034360094 | 0.20490066 |
| 1.690660314 | 2.115321388 | 0.034402565 | 0.205119088 |
| 0.134844061 | -2.115271519 | 0.034406812 | 0.205119088 |
| 0.062930803 | 2.115115257 | 0.034420125 | 0.20516837 |
| 3.386081852 | 2.114918889 | 0.034436861 | 0.205238038 |
| 0.414956 | -2.114510314 | 0.034471705 | 0.205393143 |
| 1.368442197 | -2.114495256 | 0.034472989 | 0.205393143 |
| 3.386600692 | -2.114382361 | 0.034482623 | 0.205394075 |
| 0.473890334 | -2.114375021 | 0.034483249 | 0.205394075 |
| 3.386602249 | -2.114176149 | 0.034500225 | 0.205454146 |
| 0.376767293 | -2.114138484 | 0.034503441 | 0.205454146 |
| 0.138505979 | 2.114044354 | 0.034511479 | 0.205471917 |
| 0.557000073 | -2.113738629 | 0.034537597 | 0.20559731 |
| 3.386606659 | -2.113592346 | 0.0345501 | 0.20564163 |
| 0.12571141 | 2.113483204 | 0.034559431 | 0.205652841 |
| 0.378982807 | 2.113451991 | 0.0345621 | 0.205652841 |
| 0.53097211 | 2.113371023 | 0.034569024 | 0.205663942 |
| 0.283493791 | 2.113228702 | 0.034581198 | 0.205701824 |
| 3.386093095 | 2.113146125 | 0.034588263 | 0.205701824 |
| 0.113534017 | -2.113103957 | 0.034591871 | 0.205701824 |
| 0.3193703 | -2.113006817 | 0.034600184 | 0.205701824 |

| | | | |
|---|---|---|---|
| 0.20588412 | 2.113000933 | 0.034600688 | 0.205701824 |
| 0.08561491 | -2.112817077 | 0.034616427 | 0.205765308 |
| 0.563611579 | -2.112726277 | 0.034624203 | 0.205781442 |
| 3.386614993 | -2.112491206 | 0.034644339 | 0.205871025 |
| 0.457310269 | -2.112102035 | 0.034677699 | 0.206039145 |
| 0.511574605 | 2.111701569 | 0.034712054 | 0.206213137 |
| 3.386105231 | 2.111240804 | 0.034751619 | 0.206418018 |
| 0.162508137 | 2.110916837 | 0.034779461 | 0.206553215 |
| 1.280063365 | 2.110648954 | 0.034802497 | 0.206659837 |
| 3.386110442 | 2.110425326 | 0.034821737 | 0.206743893 |
| 0.613668714 | -2.110291329 | 0.03483327 | 0.206782172 |
| 0.134744822 | -2.110038124 | 0.034855072 | 0.206881391 |
| 0.361969181 | 2.109743695 | 0.034880439 | 0.207001733 |
| 0.30266022 | 2.109136304 | 0.034932818 | 0.207272055 |
| 3.386119121 | 2.109070485 | 0.034938498 | 0.207272055 |
| 0.144584538 | 2.109038223 | 0.034941283 | 0.207272055 |
| 0.130516021 | -2.108958044 | 0.034948203 | 0.207282867 |
| 3.38664425 | -2.10864799 | 0.034974977 | 0.20741141 |
| 0.589892413 | 2.108425666 | 0.034994186 | 0.207460071 |
| 0.069767511 | 2.108348613 | 0.035000846 | 0.207460071 |
| 3.386646587 | -2.108342545 | 0.03500137 | 0.207460071 |
| 3.386124266 | 2.108269347 | 0.035007698 | 0.207460071 |
| 0.281862959 | 2.108232267 | 0.035010904 | 0.207460071 |
| 0.232725348 | -2.108198788 | 0.035013798 | 0.207460071 |
| 0.418548825 | 2.108128617 | 0.035019866 | 0.207465787 |
| 0.268464475 | -2.107848239 | 0.035044119 | 0.207578107 |
| 0.325537276 | 2.107791413 | 0.035049036 | 0.207578107 |
| 0.039437907 | 2.107621285 | 0.035063761 | 0.207616217 |
| 0.09133933 | 2.107599077 | 0.035065684 | 0.207616217 |
| 3.386130151 | 2.107354688 | 0.035086846 | 0.207711269 |
| 0.349555602 | -2.106621142 | 0.035150433 | 0.208036486 |
| 3.386659926 | -2.106602892 | 0.035152016 | 0.208036486 |
| 3.38613627 | 2.106405826 | 0.035169116 | 0.208107394 |
| 0.071160279 | 2.106203376 | 0.03518669 | 0.208181089 |
| 0.263094522 | -2.106022098 | 0.035202433 | 0.208243928 |
| 0.500394696 | 2.105787633 | 0.035222804 | 0.208334121 |
| 0.32971471 | -2.105051737 | 0.035286805 | 0.208675018 |
| 3.386145316 | 2.105006946 | 0.035290703 | 0.208675018 |
| 0.128718154 | 2.104703407 | 0.035317134 | 0.208800808 |
| 0.289718363 | 2.104604682 | 0.035325734 | 0.208800808 |
| 0.362708548 | 2.104585746 | 0.035327383 | 0.208800808 |
| 0.163078579 | 2.104481676 | 0.035336451 | 0.208804821 |
| 0.401337789 | 2.104460076 | 0.035338334 | 0.208804821 |
| 0.153466172 | -2.10430423 | 0.035351917 | 0.208829676 |
| 0.332955979 | -2.104246702 | 0.035356933 | 0.208829676 |

| | | | |
|---|---|---|---|
| 0.247512575 | -2.104235045 | 0.035357949 | 0.208829676 |
| 0.119156382 | -2.103991973 | 0.035379147 | 0.208924527 |
| 0.13053803 | 2.10386634 | 0.035390108 | 0.208958903 |
| 3.386681665 | -2.10378281 | 0.035397397 | 0.20896258 |
| 0.48072102 | -2.10372137 | 0.035402759 | 0.20896258 |
| 0.160958783 | 2.103626619 | 0.03541103 | 0.20896258 |
| 0.094984342 | 2.103618333 | 0.035411753 | 0.20896258 |
| 3.386154673 | 2.103564788 | 0.035416428 | 0.20896258 |
| 3.386156175 | 2.103333723 | 0.035436608 | 0.209051305 |
| 0.102123713 | -2.103212153 | 0.035447228 | 0.209083623 |
| 0.099933593 | 2.103051374 | 0.035461279 | 0.209136158 |
| 0.236379432 | 2.102793652 | 0.035483811 | 0.209238694 |
| 0.208336549 | 2.101991571 | 0.035554014 | 0.209592297 |
| 0.1615623 | -2.101990738 | 0.035554087 | 0.209592297 |
| 0.309021911 | 2.101495253 | 0.035597514 | 0.209795798 |
| 3.38616826 | 2.101479133 | 0.035598928 | 0.209795798 |
| 3.386171206 | 2.101028206 | 0.03563849 | 0.209978891 |
| 0.208743783 | 2.100963776 | 0.035644146 | 0.209978891 |
| 0.307062702 | -2.100948477 | 0.035645489 | 0.209978891 |
| 0.16900889 | 2.100854802 | 0.035653714 | 0.209996915 |
| 3.386177742 | 2.100029666 | 0.035726232 | 0.210386208 |
| 0.175955829 | -2.09998503 | 0.035730158 | 0.210386208 |
| 0.265874987 | -2.099751229 | 0.035750731 | 0.210476861 |
| 0.199117586 | -2.099265066 | 0.035793541 | 0.210666781 |
| 0.492465229 | 2.099249294 | 0.035794931 | 0.210666781 |
| 3.386183128 | 2.0992084 | 0.035798534 | 0.210666781 |
| 0.616878658 | -2.099084257 | 0.035809474 | 0.210700665 |
| 0.463128876 | 2.098929737 | 0.035823095 | 0.21072874 |
| 0.443072057 | 2.098912538 | 0.035824611 | 0.21072874 |
| 3.386185498 | 2.098847604 | 0.035830337 | 0.210731931 |
| 0.619664028 | 2.098617331 | 0.035850647 | 0.210746845 |
| 1.447568525 | -2.098599128 | 0.035852253 | 0.210746845 |
| 3.386187392 | 2.098559341 | 0.035855764 | 0.210746845 |
| 0.105458247 | -2.098494159 | 0.035861515 | 0.210746845 |
| 3.386722922 | -2.098480926 | 0.035862683 | 0.210746845 |
| 0.170336579 | -2.098466308 | 0.035863973 | 0.210746845 |
| 0.361072652 | 2.098299071 | 0.035878735 | 0.210775767 |
| 0.092774468 | 2.098293083 | 0.035879263 | 0.210775767 |
| 0.142239961 | -2.097728814 | 0.035929108 | 0.21100856 |
| 0.309524763 | 2.097726981 | 0.03592927 | 0.21100856 |
| 3.386729378 | -2.097657282 | 0.035935431 | 0.211014263 |
| 0.54426049 | -2.097185054 | 0.035977197 | 0.211229007 |
| 3.386735606 | -2.096864058 | 0.036005611 | 0.211351332 |
| 3.386735856 | -2.096832243 | 0.036008428 | 0.211351332 |
| 0.272729904 | 2.096746499 | 0.036016022 | 0.211365389 |

| | | | |
|---|---|---|---|
| 0.083993747 | 2.096279901 | 0.036057369 | 0.211577499 |
| 0.065342533 | 2.096010178 | 0.036081288 | 0.211681399 |
| 0.469615297 | 2.095962833 | 0.036085488 | 0.211681399 |
| 3.386207359 | 2.095533211 | 0.036123619 | 0.211858112 |
| 0.307948582 | 2.095506018 | 0.036126034 | 0.211858112 |
| 0.236395319 | -2.095405538 | 0.036134958 | 0.211879883 |
| 0.373372146 | -2.095333821 | 0.036141328 | 0.211886678 |
| 3.386749134 | -2.095146233 | 0.036157995 | 0.21195383 |
| 0.114450365 | -2.095006487 | 0.036170416 | 0.211996074 |
| 0.330887478 | 2.094807708 | 0.03618809 | 0.212050252 |
| 0.209238323 | 2.09478521 | 0.03619009 | 0.212050252 |
| 0.351818263 | 2.094723429 | 0.036195585 | 0.212051888 |
| 0.45609921 | 2.09438243 | 0.036225927 | 0.212199067 |
| 0.382526563 | -2.094247264 | 0.036237959 | 0.212238973 |
| 0.109255149 | 2.093662655 | 0.036290042 | 0.212513398 |
| 0.690680403 | 2.093562109 | 0.036299006 | 0.21253528 |
| 3.386223196 | 2.093148218 | 0.036335926 | 0.212699955 |
| 3.38622332 | 2.093129525 | 0.036337594 | 0.212699955 |
| 0.150042427 | 2.092987986 | 0.036350227 | 0.212722395 |
| 0.096613751 | 2.092921262 | 0.036356184 | 0.212722395 |
| 0.279356261 | -2.092910739 | 0.036357123 | 0.212722395 |
| 0.080603082 | -2.09261867 | 0.036383209 | 0.212844388 |
| 0.077826389 | 2.092551169 | 0.036389239 | 0.212849043 |
| 0.475068541 | 2.092302339 | 0.036411479 | 0.212910431 |
| 0.757861853 | -2.092255607 | 0.036415657 | 0.212910431 |
| 0.097172738 | 2.092248418 | 0.036416299 | 0.212910431 |
| 0.136700625 | 2.092199413 | 0.036420681 | 0.212910431 |
| 0.162122474 | 2.091960663 | 0.036442035 | 0.212987035 |
| 0.711121309 | -2.091935768 | 0.036444262 | 0.212987035 |
| 0.952992744 | 2.091713591 | 0.036464144 | 0.213072602 |
| 0.330708022 | -2.091428965 | 0.036489628 | 0.213190874 |
| 0.186226245 | -2.09109242 | 0.03651978 | 0.213336382 |
| 3.38678663 | -2.090420464 | 0.036580046 | 0.213606475 |
| 3.386241545 | 2.090401182 | 0.036581777 | 0.213606475 |
| 3.386241545 | 2.090401182 | 0.036581777 | 0.213606475 |
| 0.303599461 | -2.090187594 | 0.036600952 | 0.213664568 |
| 0.311085869 | -2.090120696 | 0.036606959 | 0.213664568 |
| 3.386789168 | -2.090102458 | 0.036608597 | 0.213664568 |
| 0.07623536 | 2.090056257 | 0.036612746 | 0.213664568 |
| 0.183949931 | -2.089782948 | 0.036637302 | 0.213777184 |
| 0.588766733 | 2.089676736 | 0.036646848 | 0.213802203 |
| 0.184788843 | 2.089290784 | 0.036681556 | 0.213973986 |
| 3.386249963 | 2.089146788 | 0.036694512 | 0.21400555 |
| 0.266794277 | -2.089113653 | 0.036697494 | 0.21400555 |
| 0.503418765 | -2.088977368 | 0.036709761 | 0.214046385 |

| | | | |
|---|---|---|---|
| 1.000529341 | 2.088810382 | 0.036724795 | 0.214093133 |
| 3.38680028 | -2.088712898 | 0.036733575 | 0.214093133 |
| 3.38680028 | -2.088712898 | 0.036733575 | 0.214093133 |
| 0.269719407 | -2.088576008 | 0.036745907 | 0.214134309 |
| 0.122195384 | -2.088315991 | 0.03676934 | 0.214220639 |
| 0.709508607 | -2.088294705 | 0.036771259 | 0.214220639 |
| 0.981121378 | -2.088097942 | 0.036789001 | 0.214276303 |
| 3.386805419 | -2.088071848 | 0.036791354 | 0.214276303 |
| 1.661961164 | 2.087963636 | 0.036801115 | 0.214302454 |
| 0.234776359 | 2.087731309 | 0.036822079 | 0.214393825 |
| 0.087496576 | -2.087622176 | 0.03683193 | 0.214420477 |
| 0.238549519 | -2.087509676 | 0.036842087 | 0.214448903 |
| 0.08591613 | 2.087333262 | 0.03685802 | 0.214510933 |
| 3.386813828 | -2.087024885 | 0.036885885 | 0.21455851 |
| 3.386264552 | 2.086981575 | 0.0368898 | 0.21455851 |
| 0.224749962 | -2.086971921 | 0.036890673 | 0.21455851 |
| 0.157641028 | -2.086954782 | 0.036892222 | 0.21455851 |
| 0.115362901 | -2.086852688 | 0.036901453 | 0.21455851 |
| 3.386815362 | -2.086834084 | 0.036903135 | 0.21455851 |
| 3.386815362 | -2.086834084 | 0.036903135 | 0.21455851 |
| 0.102597504 | -2.086664913 | 0.036918435 | 0.214607812 |
| 0.309759809 | -2.086623609 | 0.036922171 | 0.214607812 |
| 0.199180127 | 2.086295552 | 0.036951859 | 0.214749671 |
| 0.531957062 | -2.086081523 | 0.036971239 | 0.214831591 |
| 0.150182452 | 2.085700484 | 0.037005763 | 0.214995169 |
| 0.861059823 | -2.085654113 | 0.037009966 | 0.214995169 |
| 0.26736884 | -2.085552251 | 0.0370192 | 0.215018093 |
| 0.217631488 | 2.085391411 | 0.037033786 | 0.215072085 |
| 3.386275878 | 2.085308034 | 0.037041349 | 0.215085283 |
| 3.386276397 | 2.085231515 | 0.037048291 | 0.215094873 |
| 0.067599054 | 2.085015914 | 0.037067856 | 0.21517774 |
| 0.497252279 | -2.084826893 | 0.037085017 | 0.215246625 |
| 0.13201185 | -2.084476321 | 0.037116862 | 0.215389806 |
| 0.293771918 | 2.0844387 | 0.037120281 | 0.215389806 |
| 0.214176438 | -2.08422723 | 0.037139503 | 0.21544251 |
| 0.103214229 | -2.084222187 | 0.037139961 | 0.21544251 |
| 0.390096654 | -2.084095965 | 0.037151439 | 0.215478346 |
| 0.214022476 | 2.083689081 | 0.037188458 | 0.215657382 |
| 3.386841153 | -2.08364011 | 0.037192916 | 0.215657382 |
| 0.125696866 | 2.083399182 | 0.037214853 | 0.215753812 |
| 0.395457597 | 2.083265017 | 0.037227074 | 0.215793892 |
| 0.362777573 | -2.083049496 | 0.037246712 | 0.215861978 |
| 0.268782252 | -2.082976554 | 0.037253361 | 0.215861978 |
| 3.386291835 | 2.082961347 | 0.037254747 | 0.215861978 |
| 0.175026549 | -2.082814917 | 0.037268097 | 0.215908564 |

| | | | |
|---|---|---|---|
| 3.386849399 | -2.082623977 | 0.037285512 | 0.215978678 |
| 0.186464613 | 2.082136399 | 0.037330013 | 0.216205649 |
| 0.185770287 | 2.081985092 | 0.037343831 | 0.216254878 |
| 0.12247072 | -2.081694642 | 0.03737037 | 0.216377127 |
| 0.150818457 | 2.081637585 | 0.037375586 | 0.216377127 |
| 0.075208564 | 2.081536548 | 0.037384822 | 0.216399788 |
| 3.386858756 | -2.081473747 | 0.037390565 | 0.216402217 |
| 0.307808247 | 2.081397488 | 0.037397538 | 0.216411773 |
| 0.123164434 | 2.081234056 | 0.037412488 | 0.216467472 |
| 1.750355219 | 2.081160974 | 0.037419174 | 0.216475354 |
| 0.276493467 | -2.080985432 | 0.03743524 | 0.216537483 |
| 0.893113671 | 2.080791359 | 0.037453007 | 0.216579095 |
| 0.607351317 | -2.080790489 | 0.037453087 | 0.216579095 |
| 3.386308546 | 2.080517446 | 0.037478097 | 0.216688996 |
| 3.386866969 | -2.080466651 | 0.037482751 | 0.216688996 |
| 0.324516739 | -2.080069025 | 0.037519202 | 0.216868883 |
| 3.386872729 | -2.079761836 | 0.037547383 | 0.217000925 |
| 0.256446232 | 2.078923399 | 0.037624392 | 0.21741061 |
| 0.196578728 | -2.078873652 | 0.037628965 | 0.21741061 |
| 0.098029105 | -2.078672021 | 0.037647506 | 0.217471618 |
| 0.125181514 | -2.078642497 | 0.037650222 | 0.217471618 |
| 3.386323044 | 2.078408246 | 0.037671774 | 0.217565196 |
| 0.144173622 | -2.078171608 | 0.037693556 | 0.217660077 |
| 3.386887716 | -2.07793319 | 0.037715513 | 0.21775594 |
| 3.386890142 | -2.077637928 | 0.03774272 | 0.217882084 |
| 0.56351149 | 2.077116479 | 0.03779081 | 0.218128727 |
| 3.386334082 | 2.076809531 | 0.037819142 | 0.218160219 |
| 3.386334082 | 2.076809531 | 0.037819142 | 0.218160219 |
| 3.386334082 | 2.076809531 | 0.037819142 | 0.218160219 |
| 3.386334082 | 2.076809531 | 0.037819142 | 0.218160219 |
| 0.17921892 | 2.076766725 | 0.037823095 | 0.218160219 |
| 0.117262169 | -2.07666993 | 0.037832034 | 0.218180827 |
| 3.386899136 | -2.076545015 | 0.037843572 | 0.218216418 |
| 0.54701175 | 2.076218627 | 0.037873735 | 0.218359377 |
| 0.249414518 | -2.076128962 | 0.037882025 | 0.218376206 |
| 0.287444903 | -2.075721942 | 0.037919675 | 0.218562257 |
| 0.504062531 | -2.075436832 | 0.037946068 | 0.218683376 |
| 0.506267332 | 2.075354792 | 0.037953665 | 0.21869616 |
| 0.138439091 | 2.075237526 | 0.037964526 | 0.218727747 |
| 0.436821623 | -2.074953084 | 0.037990883 | 0.218831833 |
| 3.386912498 | -2.074926394 | 0.037993357 | 0.218831833 |
| 0.233769336 | 2.074771862 | 0.038007684 | 0.218883343 |
| 0.685971696 | 2.074307669 | 0.038050746 | 0.219100302 |
| 0.282468316 | 2.074186657 | 0.038061979 | 0.219133948 |
| 3.38692061 | -2.073946714 | 0.03808426 | 0.219173271 |

| | | | |
|---|---|---|---|
| 3.386354005 | 2.073938618 | 0.038085012 | 0.219173271 |
| 0.58548631 | -2.073908052 | 0.038087851 | 0.219173271 |
| 3.386921185 | -2.073877435 | 0.038090695 | 0.219173271 |
| 0.579618719 | -2.073822891 | 0.038095762 | 0.219173271 |
| 0.192994472 | -2.073689684 | 0.03810814 | 0.219213463 |
| 3.386925516 | -2.07335533 | 0.038139223 | 0.219361229 |
| 0.22501818 | 2.073206758 | 0.038153042 | 0.219387523 |
| 3.386359221 | 2.073190154 | 0.038154586 | 0.219387523 |
| 0.649609058 | 2.073108186 | 0.038162212 | 0.219400344 |
| 0.148410399 | 2.072766566 | 0.038194009 | 0.219548605 |
| 0.138948434 | -2.072689989 | 0.03820114 | 0.219548605 |
| 0.446015477 | -2.072633247 | 0.038206424 | 0.219548605 |
| 3.386931799 | -2.07259915 | 0.0382096 | 0.219548605 |
| 0.201286782 | 2.072507951 | 0.038218096 | 0.219566388 |
| 0.338490255 | -2.072393345 | 0.038228774 | 0.219588517 |
| 0.16397094 | 2.072350682 | 0.038232749 | 0.219588517 |
| 0.319700845 | -2.072208237 | 0.038246026 | 0.219633744 |
| 0.141970415 | -2.072008079 | 0.038264688 | 0.219709882 |
| 0.202339791 | 2.071911006 | 0.038273741 | 0.219729655 |
| 0.093818326 | 2.071855273 | 0.03827894 | 0.219729655 |
| 0.187167106 | -2.071416917 | 0.038319851 | 0.219933444 |
| 3.386372428 | 2.07130099 | 0.038330677 | 0.219964525 |
| 0.180771242 | -2.071049099 | 0.038354208 | 0.220068499 |
| 0.569641923 | 2.070972775 | 0.03836134 | 0.220078365 |
| 0.524586715 | -2.070781374 | 0.038379232 | 0.22013039 |
| 0.11595437 | -2.070759925 | 0.038381237 | 0.22013039 |
| 0.196703169 | -2.070305401 | 0.038423754 | 0.22028228 |
| 0.756339232 | -2.070292377 | 0.038424973 | 0.22028228 |
| 3.386951344 | -2.070255215 | 0.038428451 | 0.22028228 |
| 0.126937758 | -2.070241867 | 0.0384297 | 0.22028228 |
| 0.146386704 | 2.070134594 | 0.038439742 | 0.22028228 |
| 3.386380647 | 2.070129407 | 0.038440228 | 0.22028228 |
| 0.691644321 | 2.06998621 | 0.038453636 | 0.220328062 |
| 0.205101879 | -2.069841074 | 0.03846723 | 0.220374893 |
| 0.157547195 | -2.06950319 | 0.038498892 | 0.22051283 |
| 0.320279513 | -2.069455339 | 0.038503378 | 0.22051283 |
| 0.569771919 | -2.069410546 | 0.038507578 | 0.22051283 |
| 0.254062703 | 2.069129825 | 0.038533906 | 0.220602995 |
| 3.386387697 | 2.069126958 | 0.038534175 | 0.220602995 |
| 0.120382229 | -2.069004943 | 0.038545623 | 0.220637468 |
| 0.076930754 | -2.068436831 | 0.038598965 | 0.2209117 |
| 3.386393137 | 2.068355154 | 0.038606639 | 0.220924522 |
| 0.131371107 | -2.068249179 | 0.038616598 | 0.220950413 |
| 0.154928008 | -2.067886036 | 0.038650741 | 0.22111465 |
| 0.248137249 | 2.067791973 | 0.038659589 | 0.221134154 |

| | | | |
|---|---|---|---|
| 0.349735331 | 2.067719522 | 0.038666405 | 0.221142031 |
| 0.196038523 | 2.067618257 | 0.038675934 | 0.221165418 |
| 0.254607179 | -2.067549389 | 0.038682415 | 0.221171375 |
| 0.188103421 | -2.067469283 | 0.038689956 | 0.221183383 |
| 0.858486017 | -2.067210658 | 0.038714308 | 0.221291487 |
| 3.386402385 | 2.067046089 | 0.038729811 | 0.221348984 |
| 0.205005605 | -2.066814302 | 0.038751655 | 0.221442699 |
| 0.130462542 | -2.066456238 | 0.03878542 | 0.221596671 |
| 0.720035376 | 2.066412991 | 0.0387895 | 0.221596671 |
| 0.314045074 | -2.066108172 | 0.038818267 | 0.221729853 |
| 3.386988137 | -2.065877139 | 0.038840082 | 0.221807942 |
| 0.18071729 | 2.065847845 | 0.038842849 | 0.221807942 |
| 0.197088894 | 2.065717627 | 0.03885515 | 0.22182577 |
| 0.303137264 | 2.065699288 | 0.038856883 | 0.22182577 |
| 0.197060046 | -2.065612046 | 0.038865126 | 0.221841681 |
| 0.161379215 | 2.065483251 | 0.038877299 | 0.22184736 |
| 0.173075426 | -2.065430246 | 0.038882309 | 0.22184736 |
| 0.278552973 | -2.065421144 | 0.03888317 | 0.22184736 |
| 0.141874837 | -2.065365468 | 0.038888433 | 0.22184736 |
| 0.120237148 | 2.065312907 | 0.038893403 | 0.22184736 |
| 0.203974014 | -2.065020854 | 0.038921027 | 0.221973786 |
| 3.386417281 | 2.064946016 | 0.038928108 | 0.221983034 |
| 0.183157596 | -2.064826584 | 0.038939412 | 0.222001091 |
| 0.338748563 | 2.064756688 | 0.038946028 | 0.222001091 |
| 0.35135659 | -2.064697421 | 0.038951639 | 0.222001091 |
| 3.38641916 | 2.06468182 | 0.038953116 | 0.222001091 |
| 0.133504243 | 2.064127682 | 0.039005612 | 0.222259587 |
| 0.207896537 | 2.064087662 | 0.039009406 | 0.222259587 |
| 0.178623693 | -2.063994571 | 0.039018231 | 0.222278723 |
| 0.418740027 | -2.06389009 | 0.039028139 | 0.222304015 |
| 0.187618835 | 2.063774824 | 0.039039071 | 0.222335139 |
| 0.472450976 | -2.063545564 | 0.039060823 | 0.222427865 |
| 3.387010645 | -2.063220737 | 0.039091661 | 0.222554291 |
| 1.031442856 | 2.06318954 | 0.039094624 | 0.222554291 |
| 0.150909566 | 2.063138758 | 0.039099447 | 0.222554291 |
| 0.487321412 | 2.063018986 | 0.039110824 | 0.222587892 |
| 0.263078572 | -2.06292944 | 0.039119333 | 0.222605154 |
| 3.386432787 | 2.062770723 | 0.039134417 | 0.222659827 |
| 3.38701723 | -2.062446647 | 0.039165232 | 0.222803975 |
| 1.456201426 | -2.062220076 | 0.039186788 | 0.22287868 |
| 0.208148987 | -2.062193392 | 0.039189328 | 0.22287868 |
| 1.346235294 | 2.061926189 | 0.039214764 | 0.222929791 |
| 1.346235294 | 2.061926189 | 0.039214764 | 0.222929791 |
| 1.346235294 | 2.061926189 | 0.039214764 | 0.222929791 |
| 0.434373163 | -2.061651873 | 0.039240892 | 0.223021332 |

| | | | |
|---|---|---|---|
| 0.412587188 | 2.061576896 | 0.039248036 | 0.223021332 |
| 1.70267873 | -2.06152938 | 0.039252564 | 0.223021332 |
| 0.961683835 | -2.061526819 | 0.039252808 | 0.223021332 |
| 0.179877617 | -2.061468092 | 0.039258405 | 0.223021966 |
| 0.112794239 | -2.061207295 | 0.039283268 | 0.223132035 |
| 3.386444397 | 2.061149259 | 0.039288803 | 0.2231323 |
| 0.12462562 | 2.060922314 | 0.039310452 | 0.223203899 |
| 3.387030405 | -2.060902014 | 0.039312389 | 0.223203899 |
| 1.057901372 | -2.060776606 | 0.039324357 | 0.223216808 |
| 3.386447168 | 2.060763135 | 0.039325643 | 0.223216808 |
| 0.19953578 | 2.060610832 | 0.039340183 | 0.223268166 |
| 3.387033433 | -2.060547845 | 0.039346197 | 0.223271134 |
| 0.259850671 | 2.059900113 | 0.039408091 | 0.223573041 |
| 0.204847168 | -2.059875979 | 0.039410399 | 0.223573041 |
| 3.386454617 | 2.05972691 | 0.039424655 | 0.223622717 |
| 0.093394767 | -2.059631871 | 0.039433747 | 0.223643086 |
| 0.362121774 | -2.059450576 | 0.039451095 | 0.223690322 |
| 0.176749862 | -2.059429844 | 0.039453079 | 0.223690322 |
| 0.616348772 | -2.059277928 | 0.039467622 | 0.223741573 |
| 0.211472287 | -2.058955864 | 0.039498467 | 0.223873167 |
| 0.335573859 | 2.058920582 | 0.039501847 | 0.223873167 |
| 0.223031098 | -2.058858522 | 0.039507793 | 0.223875661 |
| 3.387048528 | -2.05878645 | 0.0395147 | 0.223883596 |
| 0.314356084 | -2.058381719 | 0.039553505 | 0.224072233 |
| 0.320674278 | -2.058121444 | 0.039578477 | 0.224182463 |
| 1.702428999 | -2.057849686 | 0.039604565 | 0.224298983 |
| 0.271137345 | -2.057429895 | 0.039644892 | 0.224496103 |
| 0.534865635 | -2.057043641 | 0.039682028 | 0.224642237 |
| 0.330497129 | 2.056998418 | 0.039686378 | 0.224642237 |
| 0.324321125 | -2.056989103 | 0.039687274 | 0.224642237 |
| 0.305197886 | -2.056690998 | 0.039715959 | 0.224747687 |
| 0.163225002 | 2.056680602 | 0.039716959 | 0.224747687 |
| 0.18249079 | 2.056276258 | 0.039755895 | 0.22493671 |
| 0.305377168 | 2.056128235 | 0.039770157 | 0.224975724 |
| 0.320534425 | 2.056089838 | 0.039773858 | 0.224975724 |
| 0.211433323 | 2.055886781 | 0.039793431 | 0.225055126 |
| 1.361886713 | 2.055745034 | 0.039807099 | 0.225101115 |
| 0.370518322 | -2.055684963 | 0.039812892 | 0.225102569 |
| 0.286587864 | 2.055607448 | 0.039820369 | 0.225113539 |
| 3.386485206 | 2.055497704 | 0.039830957 | 0.225142091 |
| 0.141745269 | 2.055287562 | 0.039851238 | 0.22520123 |
| 3.386486829 | 2.055274512 | 0.039852498 | 0.22520123 |
| 0.390158378 | -2.055106587 | 0.039868711 | 0.22526154 |
| 0.189350412 | 2.054368558 | 0.039940034 | 0.225633166 |
| 3.386494665 | 2.054198386 | 0.039956495 | 0.225694798 |

| | | | |
|---|---|---|---|
| 0.300501196 | 2.054085917 | 0.039967377 | 0.225724908 |
| 0.289182091 | 2.053996807 | 0.039976001 | 0.225742255 |
| 3.386496796 | 2.053906095 | 0.039984781 | 0.225760483 |
| 0.933311925 | -2.053831062 | 0.039992045 | 0.225770145 |
| 0.17774595 | 2.053709624 | 0.040003805 | 0.225774814 |
| 1.745080947 | 2.053707826 | 0.040003979 | 0.225774814 |
| 0.139701426 | 2.053415813 | 0.040032267 | 0.22590311 |
| 0.515742806 | 2.053249305 | 0.040048405 | 0.225938283 |
| 0.873761377 | -2.053236831 | 0.040049614 | 0.225938283 |
| 0.474713741 | -2.053131301 | 0.040059845 | 0.225964647 |
| 0.418065198 | 2.052946516 | 0.040077765 | 0.226034369 |
| 0.489837098 | -2.052867055 | 0.040085473 | 0.226046485 |
| 1.429280974 | -2.052768002 | 0.040095083 | 0.226069324 |
| 3.387101149 | -2.052701913 | 0.040101496 | 0.226074132 |
| 1.014066451 | 2.051994495 | 0.040170197 | 0.226430041 |
| 0.081216619 | 2.051532865 | 0.040215083 | 0.226641203 |
| 0.447704675 | -2.051494573 | 0.040218808 | 0.226641203 |
| 1.641916917 | -2.051342336 | 0.04023362 | 0.226693256 |
| 1.073614722 | -2.050775658 | 0.040288799 | 0.226923801 |
| 0.205745805 | -2.050774345 | 0.040288927 | 0.226923801 |
| 0.318694755 | 2.05075018 | 0.040291281 | 0.226923801 |
| 0.434911535 | -2.050100261 | 0.040354648 | 0.227240789 |
| 3.3865252 | 2.050030295 | 0.040361475 | 0.227240789 |
| 0.326075245 | -2.05000102 | 0.040364331 | 0.227240789 |
| 3.38652719 | 2.049760124 | 0.040387845 | 0.227341684 |
| 0.262531062 | 2.049517907 | 0.040411499 | 0.227443343 |
| 0.37085099 | -2.04927703 | 0.040435033 | 0.227544303 |
| 0.401659234 | -2.049182103 | 0.040444311 | 0.227565017 |
| 0.320143652 | 2.049097765 | 0.040452556 | 0.227571433 |
| 0.287927417 | -2.04903529 | 0.040458664 | 0.227571433 |
| 0.294921061 | 2.048946797 | 0.040467318 | 0.227571433 |
| 0.575102335 | -2.04894145 | 0.04046784 | 0.227571433 |
| 0.168507557 | -2.048808896 | 0.040480806 | 0.22761286 |
| 0.341681807 | 2.04869945 | 0.040491513 | 0.227627607 |
| 0.23123019 | 2.048577949 | 0.040503403 | 0.227627607 |
| 0.9192984 | -2.048564817 | 0.040504688 | 0.227627607 |
| 0.166409296 | -2.048553224 | 0.040505823 | 0.227627607 |
| 3.386538302 | 2.048254285 | 0.04053509 | 0.227760598 |
| 0.435717217 | 2.048149388 | 0.040545364 | 0.227786846 |
| 0.178653083 | 2.047838176 | 0.040575858 | 0.227926671 |
| 0.369678461 | -2.047539546 | 0.040605138 | 0.228059636 |
| 0.182629996 | 2.047468524 | 0.040612104 | 0.228067257 |
| 0.105716231 | 2.047025131 | 0.040655617 | 0.228280083 |
| 0.144558691 | 2.046576519 | 0.040699682 | 0.228495952 |
| 0.267757294 | 2.046517798 | 0.040705453 | 0.228496799 |

| | | | |
|---|---|---|---|
| 0.148773067 | -2.046112212 | 0.040745332 | 0.22868908 |
| 3.386555529 | 2.045930042 | 0.040763254 | 0.228748206 |
| 0.109006566 | 2.045890773 | 0.040767118 | 0.228748206 |
| 3.387166004 | -2.045319377 | 0.040823382 | 0.229032296 |
| 3.38656108 | 2.045183845 | 0.040836737 | 0.229047834 |
| 0.694634912 | 2.045153795 | 0.040839698 | 0.229047834 |
| 0.389859464 | -2.04511977 | 0.040843052 | 0.229047834 |
| 0.149193518 | 2.045004468 | 0.040854418 | 0.229079977 |
| 0.292611077 | 2.044706716 | 0.040883781 | 0.229213014 |
| 0.223602214 | 2.044623885 | 0.040891953 | 0.229227219 |
| 0.155007267 | -2.044492487 | 0.040904919 | 0.229268292 |
| 0.229401134 | -2.04425685 | 0.04092818 | 0.229367047 |
| 0.136326738 | -2.044115101 | 0.040942178 | 0.229407152 |
| 0.059690688 | 2.044070119 | 0.040946621 | 0.229407152 |
| 0.136735784 | 2.04390568 | 0.040962866 | 0.229436864 |
| 0.075407384 | 2.043876637 | 0.040965736 | 0.229436864 |
| 0.204049485 | 2.04384509 | 0.040968853 | 0.229436864 |
| 0.464293334 | 2.043524739 | 0.041000521 | 0.229543413 |
| 3.387182284 | -2.043485897 | 0.041004362 | 0.229543413 |
| 0.060716951 | 2.043481307 | 0.041004816 | 0.229543413 |
| 0.115067874 | -2.043283859 | 0.041024346 | 0.229606527 |
| 0.598656972 | 2.043253149 | 0.041027385 | 0.229606527 |
| 0.251748986 | 2.043147205 | 0.041037868 | 0.229633587 |
| 0.144008851 | -2.04298811 | 0.041053615 | 0.22969009 |
| 0.185699243 | 2.042877653 | 0.041064551 | 0.229719664 |
| 0.126883011 | -2.042753164 | 0.041076879 | 0.229748982 |
| 3.386579547 | 2.042710614 | 0.041081094 | 0.229748982 |
| 0.089532264 | 2.042637822 | 0.041088304 | 0.229757704 |
| 0.290316326 | -2.042577294 | 0.041094301 | 0.229759637 |
| 0.294299053 | 2.042453732 | 0.041106544 | 0.229796492 |
| 3.386582406 | 2.042328952 | 0.041118912 | 0.229834029 |
| 0.545895808 | -2.042062097 | 0.041145372 | 0.229950314 |
| 0.121648824 | -2.041774288 | 0.041173926 | 0.230078268 |
| 0.237782273 | -2.041628819 | 0.041188364 | 0.230113634 |
| 0.548142406 | -2.041546079 | 0.041196579 | 0.230113634 |
| 0.336642132 | -2.041539478 | 0.041197234 | 0.230113634 |
| 0.147638236 | -2.041347523 | 0.041216297 | 0.230188487 |
| 0.656921868 | 2.04119876 | 0.041231075 | 0.230239396 |
| 0.160025583 | 2.041101794 | 0.04124071 | 0.230261575 |
| 0.230821646 | 2.040984652 | 0.041252353 | 0.230294955 |
| 0.121886949 | -2.040796668 | 0.041271042 | 0.230356334 |
| 0.092474984 | 2.040735606 | 0.041277114 | 0.230356334 |
| 0.345168084 | 2.040606837 | 0.041289922 | 0.230356334 |
| 0.085144338 | 2.040554915 | 0.041295087 | 0.230356334 |
| 3.386596147 | 2.040499434 | 0.041300607 | 0.230356334 |

| | | | |
| --- | --- | --- | --- |
| 0.368665602 | 2.040477157 | 0.041302824 | 0.230356334 |
| 0.168624119 | -2.040475312 | 0.041303007 | 0.230356334 |
| 0.313339368 | -2.039987335 | 0.041351587 | 0.230595643 |
| 0.292099407 | -2.039790801 | 0.041371166 | 0.230673188 |
| 0.973567264 | -2.039218958 | 0.04142818 | 0.230959345 |
| 0.971404885 | -2.039162124 | 0.04143385 | 0.230959345 |
| 3.386607825 | 2.038950732 | 0.041454945 | 0.231002775 |
| 0.193620872 | 2.038945359 | 0.041455481 | 0.231002775 |
| 0.110191263 | 2.038863729 | 0.04146363 | 0.231002775 |
| 3.387223702 | -2.038856339 | 0.041464368 | 0.231002775 |
| 0.27275103 | 2.038713602 | 0.041478619 | 0.231029163 |
| 1.045952887 | -2.038695086 | 0.041480468 | 0.231029163 |
| 0.27913654 | 2.038459307 | 0.04150402 | 0.231125922 |
| 0.119416678 | -2.038407362 | 0.041509211 | 0.231125922 |
| 3.387230023 | -2.03815414 | 0.04153452 | 0.23123518 |
| 3.386614867 | 2.038019441 | 0.041547989 | 0.231262726 |
| 0.253012736 | -2.03799089 | 0.041550844 | 0.231262726 |
| 0.116080794 | 2.037828128 | 0.041567124 | 0.231321673 |
| 0.434668418 | 2.03758181 | 0.041591773 | 0.231399607 |
| 3.386618238 | 2.037574431 | 0.041592511 | 0.231399607 |
| 0.625609813 | -2.037432737 | 0.041606696 | 0.231446853 |
| 3.387239275 | -2.037128474 | 0.041637169 | 0.231584682 |
| 0.16759718 | 2.037001251 | 0.041649917 | 0.231623897 |
| 3.386626496 | 2.036486104 | 0.041701567 | 0.231879419 |
| 0.316193251 | 2.036357322 | 0.041714488 | 0.231905268 |
| 0.128498035 | 2.036326074 | 0.041717623 | 0.231905268 |
| 0.176367591 | -2.036249203 | 0.041725338 | 0.231916443 |
| 3.387249539 | -2.035993377 | 0.04175102 | 0.231956544 |
| 3.387249539 | -2.035993377 | 0.04175102 | 0.231956544 |
| 0.143453559 | 2.035978796 | 0.041752484 | 0.231956544 |
| 0.27018257 | 2.035950036 | 0.041755373 | 0.231956544 |
| 0.440295038 | -2.035616329 | 0.041788897 | 0.232111061 |
| 0.248439486 | -2.035415789 | 0.041809054 | 0.232164165 |
| 0.140675328 | -2.035407594 | 0.041809878 | 0.232164165 |
| 1.105243102 | 2.035040766 | 0.041846771 | 0.232308772 |
| 0.149843002 | 2.03503504 | 0.041847347 | 0.232308772 |
| 0.413245967 | 2.034710386 | 0.041880023 | 0.232458424 |
| 3.387261978 | -2.034621793 | 0.041888943 | 0.232476199 |
| 3.386644124 | 2.034172051 | 0.041934251 | 0.232684792 |
| 0.229418014 | -2.034082083 | 0.04194332 | 0.232684792 |
| 0.403797653 | -2.03403886 | 0.041947678 | 0.232684792 |
| 1.120653514 | 2.034021575 | 0.04194942 | 0.232684792 |
| 0.311052536 | -2.033296208 | 0.042022606 | 0.23305782 |
| 3.386651591 | 2.033195652 | 0.04203276 | 0.23305782 |
| 2.280517383 | 2.033184686 | 0.042033868 | 0.23305782 |

| | | | |
|---|---|---|---|
| 0.193314002 | -2.033085755 | 0.04204386 | 0.233081437 |
| 0.258121447 | 2.032904497 | 0.042062173 | 0.233151168 |
| 0.080560672 | 2.032609463 | 0.042091995 | 0.233284667 |
| 1.016227311 | -2.032239859 | 0.04212938 | 0.233434557 |
| 0.406593969 | -2.032228565 | 0.042130522 | 0.233434557 |
| 0.097992674 | 2.032050552 | 0.042148538 | 0.233481633 |
| 0.609689928 | -2.032031138 | 0.042150504 | 0.233481633 |
| 0.43800346 | -2.03195314 | 0.0421584 | 0.233493561 |
| 0.325376249 | 2.031789884 | 0.042174932 | 0.233526674 |
| 0.281635113 | -2.031780657 | 0.042175866 | 0.233526674 |
| 0.44746476 | 2.030553557 | 0.042300303 | 0.234183786 |
| 0.189998922 | 2.030427828 | 0.04231307 | 0.234222576 |
| 0.485362667 | -2.030138512 | 0.042342462 | 0.234353364 |
| 3.386677814 | 2.029783977 | 0.042378502 | 0.234520913 |
| 0.236237297 | 2.029709626 | 0.042386064 | 0.234530836 |
| 0.574724993 | -2.029468976 | 0.042410546 | 0.234634368 |
| 0.362708937 | -2.029298738 | 0.042427872 | 0.234681637 |
| 0.354067831 | -2.029271603 | 0.042430634 | 0.234681637 |
| 0.20199681 | 2.02847492 | 0.0425118 | 0.235098583 |
| 3.38668949 | 2.028273499 | 0.042532342 | 0.235173699 |
| 0.290115822 | 2.028195028 | 0.042540347 | 0.235173699 |
| 0.192612992 | 2.028171615 | 0.042542736 | 0.235173699 |
| 3.386690894 | 2.028092321 | 0.042550826 | 0.235186447 |
| 0.61765121 | 2.027737514 | 0.042587045 | 0.235354637 |
| 0.218513581 | -2.026838721 | 0.042678909 | 0.235830264 |
| 0.292262654 | -2.026646439 | 0.042698584 | 0.235906919 |
| 0.343979907 | -2.026506568 | 0.0427129 | 0.235953954 |
| 3.38670387 | 2.026420622 | 0.042721699 | 0.235962677 |
| 0.118522525 | -2.026347291 | 0.042729208 | 0.235962677 |
| 0.260284859 | -2.026321103 | 0.04273189 | 0.235962677 |
| 0.527032228 | -2.026087727 | 0.042755796 | 0.236032145 |
| 3.386706921 | 2.026028469 | 0.042761867 | 0.236032145 |
| 0.591483731 | 2.026028282 | 0.042761886 | 0.236032145 |
| 3.387343024 | -2.025790922 | 0.042786215 | 0.236134371 |
| 1.410337845 | -2.025269291 | 0.04283972 | 0.236397576 |
| 0.343100791 | -2.025100258 | 0.04285707 | 0.236422465 |
| 1.427065136 | 2.025018019 | 0.042865514 | 0.236422465 |
| 0.361583277 | 2.024979133 | 0.042869507 | 0.236422465 |
| 0.132820424 | 2.024968279 | 0.042870622 | 0.236422465 |
| 3.387350901 | -2.024942148 | 0.042873305 | 0.236422465 |
| 0.599943125 | 2.024740497 | 0.042894018 | 0.236491158 |
| 0.290896031 | -2.024707626 | 0.042897395 | 0.236491158 |
| 0.599039886 | -2.024490663 | 0.042919692 | 0.236581999 |
| 3.387356171 | -2.024375338 | 0.042931547 | 0.236615271 |
| 0.108929462 | -2.024303506 | 0.042938933 | 0.236622713 |

| | | | |
|---|---|---|---|
| 0.076143737 | 2.024249008 | 0.042944537 | 0.236622713 |
| 1.006451275 | -2.024152119 | 0.042954502 | 0.23664555 |
| 3.386725632 | 2.023631578 | 0.043008073 | 0.236908583 |
| 0.345417934 | -2.023476315 | 0.043024063 | 0.236957763 |
| 0.122139769 | 2.023419337 | 0.043029932 | 0.236957763 |
| 0.152325813 | -2.023375135 | 0.043034486 | 0.236957763 |
| 0.093780131 | -2.023099175 | 0.043062924 | 0.23708224 |
| 3.387370167 | -2.022873379 | 0.043086204 | 0.237118314 |
| 3.3867316 | 2.022869974 | 0.043086555 | 0.237118314 |
| 3.387370237 | -2.022865931 | 0.043086972 | 0.237118314 |
| 0.44988123 | -2.022798727 | 0.043093903 | 0.237124362 |
| 0.24941773 | -2.022629513 | 0.043111359 | 0.237188313 |
| 0.230190166 | -2.022460014 | 0.043128851 | 0.237252443 |
| 0.095394031 | 2.022390143 | 0.043136063 | 0.237260015 |
| 0.515615687 | 2.021767302 | 0.043200397 | 0.237581733 |
| 0.08805164 | 2.02170976 | 0.043206345 | 0.237582307 |
| 1.063517691 | 2.021324991 | 0.043246134 | 0.23776894 |
| 0.254906798 | -2.021183344 | 0.043260789 | 0.237817356 |
| 0.223928046 | -2.020962325 | 0.043283665 | 0.237910945 |
| 0.19367453 | -2.020899474 | 0.043290172 | 0.237914548 |
| 0.645298217 | -2.019726812 | 0.043411732 | 0.238547356 |
| 0.174880307 | -2.019626249 | 0.04342217 | 0.238547356 |
| 0.193012821 | 2.019619051 | 0.043422918 | 0.238547356 |
| 0.458025938 | 2.019516843 | 0.043433528 | 0.238573413 |
| 0.255090001 | -2.019432472 | 0.043442289 | 0.238576661 |
| 0.869247606 | 2.019398132 | 0.043445856 | 0.238576661 |
| 0.536342544 | -2.0193028 | 0.043455757 | 0.238598808 |
| 0.109439761 | 2.019212484 | 0.043465139 | 0.238618098 |
| 3.387405215 | -2.019135252 | 0.043473164 | 0.23862993 |
| 0.140912733 | -2.019041423 | 0.043482914 | 0.238630597 |
| 3.386761918 | 2.019021127 | 0.043485024 | 0.238630597 |
| 0.804333779 | 2.018846366 | 0.04350319 | 0.238698071 |
| 0.123353325 | -2.018484112 | 0.043540867 | 0.238857579 |
| 0.418517301 | -2.018453903 | 0.04354401 | 0.238857579 |
| 0.209621712 | -2.018307566 | 0.043559239 | 0.238907786 |
| 0.407299268 | 2.018249532 | 0.04356528 | 0.238907786 |
| 0.120456628 | -2.018165095 | 0.04357407 | 0.238907786 |
| 0.175658946 | 2.018140148 | 0.043576667 | 0.238907786 |
| 0.202288837 | -2.017857397 | 0.043606115 | 0.239037 |
| 3.386772779 | 2.017650698 | 0.043627653 | 0.239122824 |
| 0.181378296 | 2.017466809 | 0.043646821 | 0.239195642 |
| 0.275527383 | 2.017299717 | 0.043664245 | 0.239241921 |
| 0.156858325 | -2.017210962 | 0.043673503 | 0.239241921 |
| 0.698139412 | 2.017195115 | 0.043675156 | 0.239241921 |
| 0.079257395 | 2.01716015 | 0.043678803 | 0.239241921 |

| | | | |
|---|---|---|---|
| 0.13053184 | -2.016942771 | 0.043701486 | 0.239315262 |
| 0.194226496 | -2.01690774 | 0.043705142 | 0.239315262 |
| 0.229504995 | -2.016862626 | 0.043709851 | 0.239315262 |
| 0.478550003 | -2.016217853 | 0.0437772 | 0.239651732 |
| 0.143150207 | -2.016078061 | 0.043791814 | 0.239695265 |
| 0.211974117 | 2.016029001 | 0.043796943 | 0.239695265 |
| 0.733525298 | 2.015964377 | 0.043803701 | 0.239699983 |
| 0.189930286 | -2.0149655 | 0.043908264 | 0.240239833 |
| 0.170769524 | -2.014772102 | 0.043928533 | 0.240318395 |
| 0.258825812 | -2.014475771 | 0.043959606 | 0.240456029 |
| 0.237892739 | 2.014407042 | 0.043966816 | 0.240457609 |
| 3.386798998 | 2.014360263 | 0.043971723 | 0.240457609 |
| 1.412726678 | 2.014006079 | 0.044008895 | 0.240628519 |
| 3.386803826 | 2.013757133 | 0.044035038 | 0.240739087 |
| 0.270580196 | -2.013473889 | 0.044064799 | 0.240869401 |
| 0.147740578 | 2.013188815 | 0.04409477 | 0.241000825 |
| 0.289948957 | -2.0130917 | 0.044104983 | 0.241024249 |
| 0.625151748 | -2.012929872 | 0.044122007 | 0.241084878 |
| 0.430953457 | -2.012671585 | 0.044149191 | 0.24119154 |
| 0.114222988 | 2.012618551 | 0.044154774 | 0.24119154 |
| 0.147892356 | 2.012546376 | 0.044162373 | 0.24119154 |
| 0.094533364 | -2.01251899 | 0.044165257 | 0.24119154 |
| 0.525733233 | 2.01226549 | 0.044191958 | 0.241304947 |
| 0.763055678 | 2.01217961 | 0.044201007 | 0.241321948 |
| 0.511855501 | -2.011848208 | 0.04423594 | 0.241480245 |
| 0.884846714 | 2.011676069 | 0.044254095 | 0.241526642 |
| 0.659613921 | 2.011654969 | 0.044256321 | 0.241526642 |
| 0.102516825 | 2.011448204 | 0.044278136 | 0.2416081 |
| 0.123769797 | 2.011400869 | 0.044283132 | 0.2416081 |
| 0.373494374 | -2.010920077 | 0.044333899 | 0.241843786 |
| 0.137624844 | -2.010802605 | 0.044346311 | 0.241843786 |
| 0.627972779 | 2.010796231 | 0.044346984 | 0.241843786 |
| 0.390261998 | -2.010726009 | 0.044354405 | 0.241843786 |
| 0.082032099 | 2.010710253 | 0.04435607 | 0.241843786 |
| 1.35721953 | 2.010503271 | 0.04437795 | 0.241914525 |
| 0.142089045 | -2.010474953 | 0.044380945 | 0.241914525 |
| 0.491421094 | -2.010348725 | 0.044394293 | 0.241954849 |
| 0.409843888 | -2.009655397 | 0.044467674 | 0.242316342 |
| 3.387495916 | -2.00960945 | 0.04447254 | 0.242316342 |
| 0.18520848 | 2.009380858 | 0.044496759 | 0.242414349 |
| 0.174346463 | 2.009277965 | 0.044507663 | 0.242414349 |
| 3.387499177 | -2.00927088 | 0.044508414 | 0.242414349 |
| 0.260145891 | 2.009179279 | 0.044518124 | 0.242434758 |
| 3.386842065 | 2.009009561 | 0.04453612 | 0.242500276 |
| 0.123548057 | 2.008313059 | 0.044610035 | 0.242870221 |

| | | | |
| --- | --- | --- | --- |
| 0.120348326 | 2.008209957 | 0.044620985 | 0.242897312 |
| 0.142373025 | 2.008033325 | 0.044639751 | 0.242966931 |
| 0.998890799 | -2.007879132 | 0.044656137 | 0.243023588 |
| 0.508753598 | 2.007722999 | 0.044672735 | 0.243036246 |
| 0.54219942 | -2.007691321 | 0.044676104 | 0.243036246 |
| 0.137943638 | -2.007688572 | 0.044676396 | 0.243036246 |
| 0.357329786 | 2.007434588 | 0.044703409 | 0.243150663 |
| 3.386855374 | 2.007369372 | 0.044710348 | 0.243155874 |
| 0.101924836 | 2.006987836 | 0.044750958 | 0.243344183 |
| 0.122993105 | -2.006622024 | 0.044789924 | 0.243512358 |
| 0.146861557 | 2.006577924 | 0.044794624 | 0.243512358 |
| 0.12718294 | -2.006478083 | 0.044805265 | 0.243512358 |
| 0.259609358 | 2.006421448 | 0.044811302 | 0.243512358 |
| 0.575213478 | 2.006375285 | 0.044816223 | 0.243512358 |
| 3.386863835 | 2.006329946 | 0.044821057 | 0.243512358 |
| 0.550094741 | 2.006304123 | 0.04482381 | 0.243512358 |
| 0.330270772 | -2.006153699 | 0.044839852 | 0.243538805 |
| 0.53167227 | 2.006114451 | 0.044844038 | 0.243538805 |
| 0.116102457 | 2.006089982 | 0.044846649 | 0.243538805 |
| 0.163768249 | 2.0059009 | 0.044866822 | 0.24361582 |
| 0.513242913 | 2.005757092 | 0.044882171 | 0.243666617 |
| 0.312394915 | -2.005531235 | 0.044906285 | 0.243764985 |
| 0.210095198 | -2.00527801 | 0.044933334 | 0.243879256 |
| 3.386875648 | 2.004882797 | 0.044975578 | 0.244075955 |
| 0.199116808 | 2.004565681 | 0.045009499 | 0.244227438 |
| 0.242737044 | -2.004371184 | 0.045030314 | 0.244280053 |
| 0.177421227 | -2.004362797 | 0.045031211 | 0.244280053 |
| 0.331935594 | -2.004206995 | 0.045047892 | 0.244337937 |
| 0.200933853 | -2.004047874 | 0.045064932 | 0.244397762 |
| 0.44691524 | 2.003951825 | 0.045075221 | 0.244406729 |
| 0.392452078 | 2.003920209 | 0.045078608 | 0.244406729 |
| 0.269150802 | -2.003519666 | 0.045121539 | 0.244580919 |
| 1.663557926 | 2.003508209 | 0.045122767 | 0.244580919 |
| 3.387555953 | -2.003418202 | 0.045132419 | 0.244600627 |
| 1.74835878 | 2.003037581 | 0.045173255 | 0.24478931 |
| 0.138454386 | -2.002829909 | 0.045195548 | 0.24487748 |
| 0.547117158 | -2.002558446 | 0.045224704 | 0.244976569 |
| 0.243756918 | -2.00254743 | 0.045225887 | 0.244976569 |
| 0.138025999 | -2.002485973 | 0.04523249 | 0.244979697 |
| 3.387566393 | -2.002350601 | 0.045247037 | 0.245001949 |
| 0.376892331 | -2.00228534 | 0.045254052 | 0.245001949 |
| 0.446126413 | 2.002236165 | 0.045259338 | 0.245001949 |
| 1.385265543 | -2.002223471 | 0.045260702 | 0.245001949 |
| 0.148581425 | -2.002128555 | 0.045270907 | 0.245020036 |
| 1.907396653 | -2.002080295 | 0.045276096 | 0.245020036 |

| | | | |
|---|---|---|---|
| 0.237782191 | 2.001766474 | 0.045309853 | 0.245144663 |
| 0.082571138 | 2.001754102 | 0.045311185 | 0.245144663 |
| 0.454702397 | -2.001636558 | 0.045323834 | 0.245180475 |
| 0.161053983 | 2.001540361 | 0.045334189 | 0.245203864 |
| 1.305273435 | -2.001382942 | 0.045351137 | 0.245262909 |
| 0.521478914 | -2.001280956 | 0.045362121 | 0.245289681 |
| 0.394647876 | 2.001130547 | 0.045378323 | 0.245344663 |
| 0.18532295 | -2.000843465 | 0.045409262 | 0.245448744 |
| 0.203844314 | -2.000839885 | 0.045409648 | 0.245448744 |
| 0.094542419 | -2.000650088 | 0.045430112 | 0.245526716 |
| 0.380776841 | -2.000497898 | 0.045446527 | 0.245582786 |
| 0.285228047 | 2.000123432 | 0.045486937 | 0.24576849 |
| 0.171217158 | -2.000033195 | 0.04549668 | 0.245788467 |
| 0.922940468 | 1.999875055 | 0.045513757 | 0.245829133 |
| 0.111755854 | 1.999838891 | 0.045517664 | 0.245829133 |
| 0.908377133 | -1.999733971 | 0.045528998 | 0.245829133 |
| 0.098812553 | 1.999690776 | 0.045533665 | 0.245829133 |
| 1.304759888 | 1.999683616 | 0.045534439 | 0.245829133 |
| 0.233960726 | -1.999601797 | 0.04554328 | 0.24584422 |
| 0.153668354 | -1.999381244 | 0.04556712 | 0.245940257 |
| 0.099088552 | 1.99926543 | 0.045579642 | 0.245975193 |
| 0.268792897 | 1.999132772 | 0.04559399 | 0.246019967 |
| 0.536468899 | 1.998892528 | 0.045619983 | 0.246100433 |
| 0.101411552 | -1.998883055 | 0.045621009 | 0.246100433 |
| 0.600583457 | -1.998811891 | 0.045628711 | 0.246109329 |
| 0.176116308 | 1.998595243 | 0.045652166 | 0.246173087 |
| 0.290927037 | -1.998576551 | 0.04565419 | 0.246173087 |
| 3.387605491 | -1.998375846 | 0.045675928 | 0.246173087 |
| 3.387605491 | -1.998375846 | 0.045675928 | 0.246173087 |
| 3.387605803 | -1.998344299 | 0.045679346 | 0.246173087 |
| 0.395936204 | -1.998318873 | 0.045682101 | 0.246173087 |
| 1.097356988 | 1.99831136 | 0.045682915 | 0.246173087 |
| 0.477768761 | 1.998136226 | 0.045701893 | 0.246242721 |
| 0.421095085 | -1.998011763 | 0.045715385 | 0.246282777 |
| 1.788119066 | -1.997896632 | 0.045727868 | 0.246317389 |
| 0.234814895 | -1.997268391 | 0.045796035 | 0.246644249 |
| 0.146888001 | 1.997225605 | 0.045800681 | 0.246644249 |
| 1.371542565 | 1.996762714 | 0.045850966 | 0.246882342 |
| 0.420912724 | 1.996530434 | 0.045876216 | 0.246966718 |
| 0.279450243 | -1.996506817 | 0.045878784 | 0.246966718 |
| 0.517296075 | 1.996382201 | 0.045892337 | 0.247006967 |
| 0.290309572 | -1.996271803 | 0.045904346 | 0.247029255 |
| 0.210734976 | -1.996232427 | 0.045908629 | 0.247029255 |
| 0.274183375 | 1.995714267 | 0.045965033 | 0.247300029 |
| 0.587622851 | -1.995584383 | 0.045979181 | 0.247310802 |

| | | | |
|---|---|---|---|
| 0.540030533 | 1.995584198 | 0.045979201 | 0.247310802 |
| 0.321853416 | 1.995254813 | 0.046015096 | 0.247471132 |
| 0.63756651 | -1.994494196 | 0.046098074 | 0.24786583 |
| 0.06744704 | 1.994470333 | 0.046100679 | 0.24786583 |
| 0.410881926 | -1.994291072 | 0.046120254 | 0.247938292 |
| 0.109611559 | -1.994223627 | 0.046127621 | 0.24794188 |
| 0.098408029 | -1.994173306 | 0.046133118 | 0.24794188 |
| 0.193648506 | -1.993723827 | 0.046182244 | 0.248094942 |
| 0.154803675 | -1.993659495 | 0.046189279 | 0.248094942 |
| 3.387652613 | -1.993633628 | 0.046192108 | 0.248094942 |
| 3.387652613 | -1.993633628 | 0.046192108 | 0.248094942 |
| 3.387652613 | -1.993633628 | 0.046192108 | 0.248094942 |
| 0.480775021 | 1.993512789 | 0.046205324 | 0.248123511 |
| 0.673537714 | -1.993473412 | 0.046209632 | 0.248123511 |
| 0.321712135 | -1.993311918 | 0.046227302 | 0.248185614 |
| 0.243758987 | 1.993137685 | 0.046246372 | 0.248255216 |
| 0.09024858 | -1.993015357 | 0.046259765 | 0.248268947 |
| 0.436219764 | -1.993002779 | 0.046261143 | 0.248268947 |
| 0.162972931 | 1.99243135 | 0.04632375 | 0.248560688 |
| 0.570425018 | 1.992395039 | 0.046327731 | 0.248560688 |
| 0.623703199 | -1.992167847 | 0.046352645 | 0.248661543 |
| 0.268161436 | -1.991904265 | 0.046381563 | 0.24878385 |
| 0.200595745 | -1.991682521 | 0.046405903 | 0.248881571 |
| 0.085098838 | -1.991623468 | 0.046412386 | 0.248883515 |
| 0.759861069 | -1.991482485 | 0.046427869 | 0.248933706 |
| 0.214859422 | -1.99125143 | 0.046453252 | 0.249036963 |
| 0.095773771 | -1.991102125 | 0.046469661 | 0.249092086 |
| 0.779508129 | -1.990772999 | 0.046505849 | 0.249253205 |
| 0.364625052 | 1.990504436 | 0.046535396 | 0.249378691 |
| 0.193740522 | -1.990371089 | 0.046550072 | 0.249424464 |
| 0.364107296 | 1.990122481 | 0.046577445 | 0.249513278 |
| 0.240871107 | 1.990109075 | 0.046578921 | 0.249513278 |
| 0.210353928 | -1.98987808 | 0.046604368 | 0.249616701 |
| 0.662644768 | 1.989749445 | 0.046618543 | 0.249644128 |
| 0.67565603 | -1.98972018 | 0.046621768 | 0.249644128 |
| 0.128252224 | 1.989656225 | 0.046628818 | 0.249648996 |
| 0.136464616 | 1.989248572 | 0.046673773 | 0.249856783 |
| 0.277844268 | 1.989178928 | 0.046681457 | 0.249865018 |
| 0.674744617 | 1.989016977 | 0.046699329 | 0.249900105 |
| 0.289061194 | 1.989008137 | 0.046700305 | 0.249900105 |
| 3.387704949 | -1.988427193 | 0.046764464 | 0.250182683 |
| 0.918245461 | 1.988410885 | 0.046766266 | 0.250182683 |
| 0.170678266 | 1.988300838 | 0.046778428 | 0.250182683 |
| 0.162265663 | 1.988257325 | 0.046783238 | 0.250182683 |
| 0.36200997 | -1.988251528 | 0.046783879 | 0.250182683 |

| | | | |
|---|---|---|---|
| 0.417052864 | 1.987962433 | 0.046815845 | 0.250320703 |
| 0.293088798 | -1.987881413 | 0.046824807 | 0.2503357 |
| 0.154508369 | 1.987820705 | 0.046831523 | 0.250338688 |
| 3.387713204 | -1.987611686 | 0.046854653 | 0.250429404 |
| 0.657063175 | 1.987434691 | 0.046874247 | 0.250501198 |
| 0.725864337 | 1.987323104 | 0.046886603 | 0.250534302 |
| 0.068730779 | -1.986759511 | 0.046949053 | 0.250835035 |
| 0.235872908 | -1.986644632 | 0.046961792 | 0.250870125 |
| 3.387725252 | -1.986424331 | 0.046986227 | 0.250967686 |
| 3.38703439 | 1.985895649 | 0.047044912 | 0.251248132 |
| 0.174513429 | -1.985804607 | 0.047055024 | 0.251269131 |
| 0.217016652 | 1.985730779 | 0.047063225 | 0.251279924 |
| 1.064535046 | 1.98566156 | 0.047070916 | 0.251287986 |
| 1.078721127 | 1.985521254 | 0.047086508 | 0.251338222 |
| 1.711560143 | 1.985263382 | 0.047115176 | 0.251435975 |
| 0.389664748 | 1.9852029 | 0.047121902 | 0.251435975 |
| 0.911427119 | 1.985189666 | 0.047123374 | 0.251435975 |
| 0.390685677 | 1.984849383 | 0.047161231 | 0.251604953 |
| 3.387745367 | -1.984449078 | 0.047205799 | 0.251809682 |
| 0.079067823 | -1.98436503 | 0.047215162 | 0.251826582 |
| 0.673069477 | 1.984181159 | 0.047235648 | 0.251902805 |
| 0.284397214 | -1.983895717 | 0.047267466 | 0.25203943 |
| 3.387053663 | 1.983646366 | 0.047295277 | 0.252121588 |
| 3.387053663 | 1.983646366 | 0.047295277 | 0.252121588 |
| 3.387754424 | -1.983562667 | 0.047304615 | 0.252138309 |
| 0.323590358 | -1.983293148 | 0.047334694 | 0.252239382 |
| 0.141802758 | -1.983257909 | 0.047338628 | 0.252239382 |
| 0.102304584 | 1.983226017 | 0.047342189 | 0.252239382 |
| 3.387762413 | -1.98278224 | 0.047391759 | 0.252470404 |
| 0.47512428 | -1.982701272 | 0.047400807 | 0.252485527 |
| 0.37962362 | 1.982591952 | 0.047413027 | 0.252517534 |
| 0.170893135 | 1.982516361 | 0.047421478 | 0.252529464 |
| 0.260135568 | 1.982020618 | 0.047476933 | 0.25278577 |
| 0.142937807 | -1.981974958 | 0.047482043 | 0.25278577 |
| 0.32313672 | 1.981904188 | 0.047489965 | 0.252794842 |
| 0.437210856 | 1.981832005 | 0.047498046 | 0.252804759 |
| 0.160228918 | -1.981510328 | 0.047534072 | 0.252922094 |
| 0.078083761 | -1.981411765 | 0.047545115 | 0.252922094 |
| 0.328977393 | -1.98132509 | 0.047554828 | 0.252922094 |
| 0.398434917 | 1.98131728 | 0.047555704 | 0.252922094 |
| 0.314907281 | 1.981314185 | 0.047556051 | 0.252922094 |
| 0.149749946 | 1.981302005 | 0.047557416 | 0.252922094 |
| 3.387077712 | 1.980856181 | 0.047607404 | 0.253154832 |
| 0.324792689 | -1.980751824 | 0.047619112 | 0.253157782 |
| 0.220929285 | 1.980740235 | 0.047620412 | 0.253157782 |

| | | | |
|---|---|---|---|
| 0.099606504 | 1.980679903 | 0.047627182 | 0.25316067 |
| 0.573000066 | -1.98024237 | 0.047676301 | 0.253388633 |
| 0.672310305 | 1.98017881 | 0.04768344 | 0.253393453 |
| 0.101240734 | 1.980055406 | 0.047697303 | 0.253411843 |
| 0.117267769 | 1.980037044 | 0.047699366 | 0.253411843 |
| 0.705468314 | 1.97985243 | 0.047720113 | 0.253488941 |
| 0.312804719 | 1.979783299 | 0.047727884 | 0.2534971 |
| 1.040545049 | 1.9794594 | 0.047764306 | 0.253657415 |
| 0.180344384 | -1.979350899 | 0.047776513 | 0.253689101 |
| 0.257705089 | 1.979271764 | 0.047785417 | 0.253696169 |
| 0.107370138 | -1.979228165 | 0.047790323 | 0.253696169 |
| 0.998561267 | 1.979013824 | 0.04781445 | 0.25379111 |
| 0.109004574 | 1.97876867 | 0.047842057 | 0.253904499 |
| 0.157985222 | -1.978622648 | 0.047858508 | 0.253915357 |
| 0.334060163 | -1.978588257 | 0.047862383 | 0.253915357 |
| 3.387805639 | -1.978584212 | 0.047862839 | 0.253915357 |
| 1.128770689 | -1.978454378 | 0.04787747 | 0.253959843 |
| 0.271254944 | -1.978367906 | 0.047887218 | 0.25397841 |
| 0.425848687 | -1.977940196 | 0.047935454 | 0.254201079 |
| 0.252463134 | -1.977839446 | 0.047946822 | 0.254228206 |
| 3.38710546 | 1.97765919 | 0.047967167 | 0.254302918 |
| 0.286052615 | -1.977148384 | 0.04802486 | 0.254575588 |
| 0.370921566 | 1.977043601 | 0.048036702 | 0.254605166 |
| 0.170975934 | 1.976574846 | 0.048089708 | 0.254852886 |
| 3.387830473 | -1.976190839 | 0.048133167 | 0.255049955 |
| 0.356457706 | 1.976053439 | 0.048148725 | 0.255092358 |
| 1.843230803 | 1.975953963 | 0.048159992 | 0.255092358 |
| 1.843230803 | 1.975953963 | 0.048159992 | 0.255092358 |
| 0.628239016 | -1.9758019 | 0.048177218 | 0.255150363 |
| 3.387123976 | 1.975539032 | 0.04820701 | 0.255274889 |
| 0.566893587 | -1.975289942 | 0.048235254 | 0.255391191 |
| 0.122825775 | -1.974958533 | 0.048272854 | 0.255556992 |
| 0.279329582 | -1.974494926 | 0.048325494 | 0.25580236 |
| 0.251751615 | -1.974334844 | 0.048343681 | 0.255860359 |
| 3.387134947 | 1.974287717 | 0.048349037 | 0.255860359 |
| 0.92918466 | -1.974073288 | 0.04837341 | 0.255956027 |
| 0.260799019 | -1.973967788 | 0.048385406 | 0.255986184 |
| 0.230866965 | 1.973514969 | 0.048436921 | 0.256199358 |
| 0.270134719 | -1.973502838 | 0.048438302 | 0.256199358 |
| 0.523446093 | -1.973180783 | 0.048474969 | 0.256359949 |
| 1.228074718 | 1.973100442 | 0.04848412 | 0.256374997 |
| 3.38714667 | 1.972954707 | 0.048500723 | 0.256396098 |
| 3.38714667 | 1.972954707 | 0.048500723 | 0.256396098 |
| 0.145646812 | -1.972767358 | 0.048522074 | 0.256445404 |
| 0.226196432 | -1.972721231 | 0.048527332 | 0.256445404 |

| | | | |
|---|---|---|---|
| 0.126376335 | 1.972706844 | 0.048528972 | 0.256445404 |
| 0.617806929 | 1.972451307 | 0.04855811 | 0.256566033 |
| 0.219548805 | -1.972370027 | 0.048567381 | 0.256578123 |
| 0.182466645 | -1.972320603 | 0.048573019 | 0.256578123 |
| 0.06938642 | 1.971949005 | 0.048615428 | 0.256760855 |
| 1.690197878 | 1.971906838 | 0.048620243 | 0.256760855 |
| 0.138896313 | 1.971153319 | 0.048706342 | 0.257182134 |
| 0.253662312 | -1.97064078 | 0.048764979 | 0.257458317 |
| 0.069379473 | 1.970542223 | 0.048776261 | 0.257484447 |
| 0.373105169 | -1.970356486 | 0.048797529 | 0.257521956 |
| 0.23730146 | -1.970356153 | 0.048797567 | 0.257521956 |
| 0.179547445 | 1.970261624 | 0.048808394 | 0.257521956 |
| 0.253507661 | -1.97025894 | 0.048808702 | 0.257521956 |
| 1.282582403 | -1.969891447 | 0.048850813 | 0.257710698 |
| 0.204425658 | -1.969679904 | 0.048875068 | 0.257805202 |
| 0.934337038 | 1.969559822 | 0.04888884 | 0.257844398 |
| 0.163439866 | 1.969245279 | 0.048924932 | 0.257981239 |
| 0.474178435 | 1.969223109 | 0.048927476 | 0.257981239 |
| 3.387180974 | 1.9690774 | 0.048944204 | 0.258035974 |
| 0.331212163 | -1.968924075 | 0.048961811 | 0.258076894 |
| 0.104387088 | 1.968843862 | 0.048971024 | 0.258076894 |
| 0.469250539 | -1.968829885 | 0.048972629 | 0.258076894 |
| 0.669685228 | -1.968788744 | 0.048977355 | 0.258076894 |
| 0.079514444 | -1.968616033 | 0.0489972 | 0.258148005 |
| 0.207981311 | -1.968443982 | 0.049016975 | 0.258218734 |
| 0.698715935 | 1.96820831 | 0.049044075 | 0.258328019 |
| 0.095454772 | 1.968105943 | 0.049055849 | 0.25835657 |
| 0.317955105 | 1.967908042 | 0.049078619 | 0.258443013 |
| 0.458445348 | -1.96754951 | 0.049119894 | 0.258626865 |
| 0.694804171 | -1.967100954 | 0.049171573 | 0.258865444 |
| 0.241953724 | -1.966722613 | 0.049215198 | 0.259061566 |
| 0.1572628 | -1.966653037 | 0.049223225 | 0.259070274 |
| 0.667626591 | -1.966435646 | 0.049248309 | 0.259168749 |
| 0.425303133 | 1.966240713 | 0.049270812 | 0.25923338 |
| 0.466802329 | 1.966218793 | 0.049273343 | 0.25923338 |
| 3.387937227 | -1.966051011 | 0.049292718 | 0.259301766 |
| 0.32685818 | -1.965901935 | 0.04930994 | 0.2593588 |
| 0.749392446 | -1.965512862 | 0.049354909 | 0.259561748 |
| 3.387213799 | 1.965399618 | 0.049368004 | 0.259581102 |
| 0.388046811 | -1.965370617 | 0.049371358 | 0.259581102 |
| 1.15442237 | 1.965267601 | 0.049383273 | 0.259610179 |
| 0.275302169 | -1.964958421 | 0.04941905 | 0.259764672 |
| 0.330136195 | 1.964802624 | 0.049437086 | 0.259825887 |
| 0.299362623 | 1.964389744 | 0.049484911 | 0.26003053 |
| 0.113639084 | 1.964356057 | 0.049488815 | 0.26003053 |

| | | | |
|---|---|---|---|
| 3.387227859 | 1.963833906 | 0.049549357 | 0.260314995 |
| 0.234385318 | 1.963775235 | 0.049556163 | 0.260317117 |
| 0.240228006 | -1.963517636 | 0.049586057 | 0.260440501 |
| 0.156279078 | -1.963377764 | 0.049602296 | 0.26046995 |
| 0.195432984 | -1.963317765 | 0.049609262 | 0.26046995 |
| 0.136337146 | 1.963303808 | 0.049610883 | 0.26046995 |
| 0.310651149 | -1.963188581 | 0.049624266 | 0.260506571 |
| 0.405641579 | -1.962838973 | 0.049664888 | 0.260681703 |
| 0.234723695 | -1.962791121 | 0.04967045 | 0.260681703 |
| 0.310381869 | -1.962671853 | 0.049684316 | 0.260720819 |
| 0.10633227 | -1.962558622 | 0.049697483 | 0.260756259 |
| 0.623874166 | 1.962144263 | 0.049745691 | 0.260975522 |
| 0.168616738 | -1.962076783 | 0.049753545 | 0.260983054 |
| 0.150923606 | -1.961992493 | 0.049763358 | 0.261000854 |
| 0.149690828 | -1.961863508 | 0.049778377 | 0.261045952 |
| 0.526075115 | 1.961412555 | 0.049830917 | 0.261287775 |
| 0.121488769 | 1.960959366 | 0.049883763 | 0.261499707 |
| 1.340873276 | -1.960955638 | 0.049884198 | 0.261499707 |
| 0.456302902 | -1.960559857 | 0.049930389 | 0.261678109 |
| 3.387257482 | 1.960553746 | 0.049931103 | 0.261678109 |
| 3.387999771 | -1.960219439 | 0.049970147 | 0.261827343 |
| 0.22747576 | 1.960199665 | 0.049972458 | 0.261827343 |
| 0.065381189 | 1.960016771 | 0.04999383 | 0.261905572 |
| 0.150827854 | 1.959956124 | 0.050000919 | 0.261908961 |
| 0.094637733 | -1.95975177 | 0.050024811 | 0.262000356 |
| 0.582486601 | -1.959515027 | 0.050052502 | 0.262108711 |
| 0.954902516 | -1.959409581 | 0.05006484 | 0.262108711 |
| 0.954902516 | -1.959409581 | 0.05006484 | 0.262108711 |
| 0.296648343 | -1.958900047 | 0.050124494 | 0.262353288 |
| 0.249714066 | -1.958809272 | 0.050135127 | 0.262353288 |
| 1.423247703 | 1.958748015 | 0.050142304 | 0.262353288 |
| 3.388015827 | -1.958735086 | 0.050143819 | 0.262353288 |
| 3.388015827 | -1.958735086 | 0.050143819 | 0.262353288 |
| 0.250947002 | 1.958557134 | 0.050164674 | 0.26242863 |
| 0.398308892 | 1.958363415 | 0.050187385 | 0.26251366 |
| 0.090334731 | -1.958035974 | 0.050225792 | 0.262648882 |
| 0.271308734 | -1.958032867 | 0.050226156 | 0.262648882 |
| 0.837166873 | 1.957835065 | 0.050249369 | 0.262736479 |
| 0.264261161 | -1.957734792 | 0.050261141 | 0.262764234 |
| 0.114536455 | 1.957547129 | 0.050283176 | 0.26284564 |
| 0.834770195 | -1.957234468 | 0.050319908 | 0.262926964 |
| 0.378548953 | -1.957229353 | 0.050320509 | 0.262926964 |
| 0.483595146 | -1.957214207 | 0.050322289 | 0.262926964 |
| 0.080954471 | 1.957194534 | 0.050324601 | 0.262926964 |
| 3.38729016 | 1.956964023 | 0.050351698 | 0.262993718 |

| | | | |
|---|---|---|---|
| 3.38729016 | 1.956964023 | 0.050351698 | 0.262993718 |
| 0.455564394 | 1.956891927 | 0.050360176 | 0.262993718 |
| 0.169008713 | 1.956812495 | 0.050369517 | 0.262993718 |
| 0.262633136 | 1.956810773 | 0.05036972 | 0.262993718 |
| 0.723830835 | -1.956612222 | 0.050393077 | 0.263081886 |
| 0.160167405 | 1.956528177 | 0.050402967 | 0.2630862 |
| 0.299611175 | -1.956495221 | 0.050406845 | 0.2630862 |
| 0.185467323 | 1.956420085 | 0.050415688 | 0.263098581 |
| 0.530493525 | -1.956346076 | 0.0504244 | 0.263110273 |
| 0.341054231 | -1.955894282 | 0.050477609 | 0.263354116 |
| 0.076103518 | 1.95575867 | 0.05049359 | 0.263378753 |
| 0.914278575 | -1.955744268 | 0.050495287 | 0.263378753 |
| 0.739779591 | 1.955653365 | 0.050506002 | 0.26340085 |
| 0.099969433 | 1.95554505 | 0.050518772 | 0.263417945 |
| 0.124826042 | 1.955358924 | 0.050540721 | 0.263417945 |
| 0.373120971 | 1.955343423 | 0.050542549 | 0.263417945 |
| 0.140094622 | 1.955338116 | 0.050543175 | 0.263417945 |
| 0.124327614 | -1.955326273 | 0.050544572 | 0.263417945 |
| 0.458840288 | -1.955295916 | 0.050548153 | 0.263417945 |
| 0.480598904 | -1.955064511 | 0.050575456 | 0.263498987 |
| 0.155681891 | -1.95505426 | 0.050576666 | 0.263498987 |
| 0.513718394 | 1.954934389 | 0.050590815 | 0.263532383 |
| 0.242906372 | 1.954890131 | 0.05059604 | 0.263532383 |
| 0.170693115 | 1.954586855 | 0.050631854 | 0.263685145 |
| 1.048171549 | 1.954481527 | 0.050644297 | 0.263716169 |
| 0.146463571 | 1.954150666 | 0.050683402 | 0.263885997 |
| 0.273742562 | 1.954067952 | 0.050693182 | 0.263903121 |
| 0.988979054 | 1.953916788 | 0.050711059 | 0.26396239 |
| 3.388076141 | -1.953204287 | 0.050795393 | 0.264367524 |
| 0.222207061 | -1.952799223 | 0.050843391 | 0.264562873 |
| 3.387328614 | 1.952777705 | 0.050845942 | 0.264562873 |
| 1.125049074 | 1.952520233 | 0.050876471 | 0.264671952 |
| 0.365729752 | -1.952491116 | 0.050879925 | 0.264671952 |
| 0.687401399 | -1.952431286 | 0.050887022 | 0.264675007 |
| 0.359868081 | -1.952184594 | 0.050916293 | 0.264793377 |
| 0.092948899 | -1.952061782 | 0.05093087 | 0.264806628 |
| 0.221007058 | -1.952053386 | 0.050931867 | 0.264806628 |
| 0.172348024 | 1.951940598 | 0.050945258 | 0.264842383 |
| 3.387339791 | 1.951568576 | 0.050989447 | 0.265038218 |
| 0.68333737 | -1.951457317 | 0.051002669 | 0.265065441 |
| 0.201386343 | -1.951414792 | 0.051007723 | 0.265065441 |
| 0.116048878 | 1.951232408 | 0.051029405 | 0.265144226 |
| 0.124772935 | 1.951116335 | 0.051043209 | 0.265182056 |
| 0.091285302 | 1.950968954 | 0.051060739 | 0.265239239 |
| 0.144390875 | -1.950903984 | 0.051068469 | 0.265245503 |

| | | | |
|---|---|---|---|
| 3.38734887 | 1.95058891 | 0.051105967 | 0.265406364 |
| 0.55926242 | 1.950482548 | 0.051118631 | 0.265414947 |
| 1.441607351 | 1.950465377 | 0.051120676 | 0.265414947 |
| 0.505088928 | -1.950187743 | 0.051153746 | 0.265552734 |
| 0.112744718 | 1.950120772 | 0.051161726 | 0.265560252 |
| 0.258384829 | -1.950027102 | 0.051172889 | 0.265584289 |
| 0.141787061 | -1.949885294 | 0.051189792 | 0.265632732 |
| 0.104877021 | -1.949839183 | 0.05119529 | 0.265632732 |
| 0.417309149 | -1.949657353 | 0.051216973 | 0.265711327 |
| 0.136666394 | 1.949206837 | 0.051270729 | 0.265946698 |
| 0.172473323 | -1.949167511 | 0.051275423 | 0.265946698 |
| 0.409196777 | 1.948999772 | 0.051295452 | 0.266016644 |
| 0.261547047 | 1.948941442 | 0.051302418 | 0.266018839 |
| 0.195411393 | -1.948609419 | 0.051342086 | 0.266190583 |
| 0.208153696 | -1.948333862 | 0.051375028 | 0.266327411 |
| 0.183388655 | 1.947847616 | 0.051433199 | 0.266594979 |
| 0.076478844 | 1.947678644 | 0.051453427 | 0.26666583 |
| 0.557174969 | -1.947618645 | 0.051460611 | 0.26666907 |
| 3.388139418 | -1.94747704 | 0.05147757 | 0.266722955 |
| 0.183729751 | -1.947232932 | 0.051506815 | 0.266840481 |
| 0.380720437 | -1.947100801 | 0.051522651 | 0.266888514 |
| 0.274711271 | -1.946544909 | 0.051589319 | 0.267199812 |
| 0.227285354 | -1.946483404 | 0.0515967 | 0.267203322 |
| 0.116316186 | -1.946429737 | 0.05160314 | 0.267203322 |
| 0.302227086 | 1.946103335 | 0.051642328 | 0.267372186 |
| 0.324605922 | -1.945974916 | 0.051657753 | 0.267389936 |
| 0.901222518 | -1.945965287 | 0.05165891 | 0.267389936 |
| 0.481703414 | -1.945849422 | 0.05167283 | 0.267395585 |
| 0.308976808 | -1.945846722 | 0.051673154 | 0.267395585 |
| 0.447101887 | 1.945670756 | 0.051694302 | 0.267463349 |
| 0.726589601 | -1.945628289 | 0.051699406 | 0.267463349 |
| 0.244034783 | -1.945501521 | 0.051714647 | 0.267508157 |
| 0.292918582 | -1.945331423 | 0.051735103 | 0.267542535 |
| 0.23018236 | 1.945306851 | 0.051738058 | 0.267542535 |
| 0.32262722 | -1.945282113 | 0.051741034 | 0.267542535 |
| 1.003036534 | 1.945151287 | 0.051756773 | 0.267545947 |
| 3.387399978 | 1.945115189 | 0.051761116 | 0.267545947 |
| 0.345084184 | -1.945070114 | 0.05176654 | 0.267545947 |
| 0.256795524 | 1.945057857 | 0.051768015 | 0.267545947 |
| 0.155241582 | 1.944995342 | 0.051775539 | 0.267550821 |
| 1.718764317 | 1.944541813 | 0.051830148 | 0.267783912 |
| 0.116397198 | 1.944511347 | 0.051833818 | 0.267783912 |
| 0.468093511 | 1.94440893 | 0.051846158 | 0.26781363 |
| 0.34623786 | -1.944056906 | 0.051888589 | 0.267998297 |
| 0.335666775 | -1.944002989 | 0.051895091 | 0.267998297 |

| | | | |
|---|---|---|---|
| 0.155388779 | -1.943667933 | 0.051935508 | 0.268153645 |
| 3.387413823 | 1.943644275 | 0.051938363 | 0.268153645 |
| 0.210724457 | 1.943042401 | 0.052011035 | 0.268494754 |
| 0.284893732 | -1.942808003 | 0.052039361 | 0.268606871 |
| 0.212329079 | 1.942259327 | 0.052105714 | 0.268915223 |
| 0.094539873 | 1.941941476 | 0.052144186 | 0.269079617 |
| 0.044793557 | -1.941705999 | 0.052172702 | 0.269192604 |
| 0.20222833 | 1.941424886 | 0.052206762 | 0.269312807 |
| 0.380065692 | 1.941404388 | 0.052209247 | 0.269312807 |
| 0.151964239 | -1.940863755 | 0.052274805 | 0.269582 |
| 3.388214411 | -1.940786639 | 0.052284162 | 0.269582 |
| 0.623230324 | -1.940776518 | 0.05228539 | 0.269582 |
| 0.130905791 | -1.940724154 | 0.052291745 | 0.269582 |
| 0.135514514 | -1.940700754 | 0.052294585 | 0.269582 |
| 0.281339209 | -1.940621869 | 0.052304159 | 0.269597175 |
| 0.065615915 | -1.940527023 | 0.052315673 | 0.269622341 |
| 3.387444505 | 1.940402359 | 0.05233081 | 0.269666169 |
| 0.467913476 | 1.940282146 | 0.05234541 | 0.269707221 |
| 0.233551487 | 1.940221179 | 0.052352816 | 0.269711199 |
| 0.207614723 | -1.939934033 | 0.052387707 | 0.269837726 |
| 0.331185547 | -1.939909832 | 0.052390649 | 0.269837726 |
| 0.359454842 | -1.939844634 | 0.052398574 | 0.269844362 |
| 3.387452417 | 1.939570349 | 0.052431927 | 0.269980793 |
| 1.016478135 | 1.93951757 | 0.052438347 | 0.269980793 |
| 0.761284567 | 1.939215449 | 0.052475109 | 0.270135856 |
| 0.140475844 | 1.939051823 | 0.052495028 | 0.27017492 |
| 0.515980293 | 1.938947542 | 0.052507726 | 0.27017492 |
| 3.387458417 | 1.938940476 | 0.052508587 | 0.27017492 |
| 0.459075672 | 1.938934801 | 0.052509278 | 0.27017492 |
| 3.387462099 | 1.938554361 | 0.052555625 | 0.270346069 |
| 0.308769531 | 1.938485306 | 0.052564042 | 0.270346069 |
| 0.121548154 | 1.938427752 | 0.052571057 | 0.270346069 |
| 0.392626428 | -1.93841114 | 0.052573082 | 0.270346069 |
| 0.224789564 | 1.93838895 | 0.052575788 | 0.270346069 |
| 0.28409945 | -1.937949507 | 0.052629383 | 0.270525574 |
| 0.346586031 | -1.937947654 | 0.052629609 | 0.270525574 |
| 0.128509162 | 1.937939059 | 0.052630658 | 0.270525574 |
| 0.644138168 | 1.937776901 | 0.052650447 | 0.270593083 |
| 0.321494173 | -1.937308328 | 0.052707665 | 0.27082258 |
| 0.270084185 | 1.937278577 | 0.0527113 | 0.27082258 |
| 0.233785468 | -1.937247599 | 0.052715084 | 0.27082258 |
| 0.407525456 | -1.936936759 | 0.052753074 | 0.270983512 |
| 0.283730276 | -1.93684172 | 0.052764694 | 0.27100473 |
| 0.236739305 | -1.93679395 | 0.052770536 | 0.27100473 |
| 0.683366144 | -1.936393813 | 0.052819487 | 0.271220499 |

| | | | |
|---|---|---|---|
| 0.22300797 | -1.936341474 | 0.052825892 | 0.271220499 |
| 0.140124918 | -1.935957732 | 0.052872878 | 0.271427459 |
| 0.248279135 | 1.935822596 | 0.052889432 | 0.271478165 |
| 0.260094806 | -1.935403646 | 0.052940782 | 0.271707438 |
| 0.584396047 | 1.935084168 | 0.052979968 | 0.271874232 |
| 0.153656503 | -1.934870551 | 0.053006183 | 0.27197443 |
| 0.251996638 | -1.934664357 | 0.053031497 | 0.272033551 |
| 0.23006346 | 1.934622992 | 0.053036577 | 0.272033551 |
| 0.142008045 | -1.934613212 | 0.053037777 | 0.272033551 |
| 0.649195489 | 1.934555601 | 0.053044853 | 0.272035523 |
| 0.423240381 | 1.934410939 | 0.053062623 | 0.272087818 |
| 0.340667547 | -1.934363635 | 0.053068434 | 0.272087818 |
| 0.105604218 | 1.934207883 | 0.053087574 | 0.272151629 |
| 3.388291798 | -1.933989828 | 0.053114378 | 0.272244535 |
| 0.163281934 | -1.933951524 | 0.053119088 | 0.272244535 |
| 1.731198694 | -1.933351055 | 0.053192966 | 0.272588811 |
| 0.156101903 | -1.932875949 | 0.053251481 | 0.272854282 |
| 0.322526654 | -1.932714522 | 0.053271375 | 0.272921822 |
| 1.02600192 | 1.932602399 | 0.053285197 | 0.272958237 |
| 3.387520282 | 1.932498885 | 0.05329796 | 0.272983606 |
| 0.239079181 | 1.932408504 | 0.053309105 | 0.272983606 |
| 0.955541745 | -1.932349185 | 0.053316421 | 0.272983606 |
| 0.449618415 | -1.932328269 | 0.053319001 | 0.272983606 |
| 1.670986234 | 1.932290018 | 0.05332372 | 0.272983606 |
| 0.999530523 | 1.932199235 | 0.05333492 | 0.273001368 |
| 0.244095684 | 1.932153047 | 0.053340618 | 0.273001368 |
| 0.135408695 | 1.932041088 | 0.053354435 | 0.273021777 |
| 0.146914172 | -1.932011906 | 0.053358036 | 0.273021777 |
| 0.428434013 | 1.931820076 | 0.053381717 | 0.273075475 |
| 0.177776939 | 1.931731324 | 0.053392676 | 0.273075475 |
| 0.25215859 | -1.931719761 | 0.053394104 | 0.273075475 |
| 0.420041148 | -1.931676301 | 0.053399472 | 0.273075475 |
| 3.387528456 | 1.931654917 | 0.053402113 | 0.273075475 |
| 0.13733743 | 1.931558511 | 0.053414021 | 0.27310202 |
| 3.387530576 | 1.931436315 | 0.053429118 | 0.27314486 |
| 0.265067721 | -1.931204336 | 0.053457788 | 0.273257072 |
| 0.321834391 | -1.931101978 | 0.053470442 | 0.273287398 |
| 0.172677404 | -1.931011174 | 0.053481671 | 0.273310428 |
| 0.551549932 | -1.930657333 | 0.053525443 | 0.273499742 |
| 0.215048582 | 1.930561968 | 0.053537245 | 0.273512631 |
| 0.232754034 | -1.930528241 | 0.053541419 | 0.273512631 |
| 0.256895629 | -1.930242399 | 0.05357681 | 0.273638953 |
| 0.304437704 | -1.930219809 | 0.053579608 | 0.273638953 |
| 0.086577314 | 1.930159582 | 0.053587068 | 0.273642678 |
| 0.151822145 | 1.930059482 | 0.053599468 | 0.273671628 |

| | | | |
| --- | --- | --- | --- |
| 0.513401456 | 1.929799834 | 0.053631644 | 0.27380153 |
| 0.106075562 | 1.929415189 | 0.05367934 | 0.27401062 |
| 0.091998002 | -1.929092456 | 0.053719385 | 0.274180614 |
| 0.085270381 | 1.928950236 | 0.05373704 | 0.274236298 |
| 0.359236499 | 1.928667253 | 0.053772184 | 0.274362105 |
| 0.221316184 | -1.928643067 | 0.053775189 | 0.274362105 |
| 0.101125436 | -1.92822613 | 0.053827005 | 0.274592018 |
| 0.318315104 | -1.928050457 | 0.05384885 | 0.274649658 |
| 0.136977463 | -1.928026626 | 0.053851814 | 0.274649658 |
| 0.11608665 | 1.927370637 | 0.053933456 | 0.27503154 |
| 1.063361821 | 1.926746385 | 0.054011244 | 0.275393675 |
| 0.142218226 | 1.926629155 | 0.054025863 | 0.27543367 |
| 0.186309957 | 1.926529969 | 0.054038234 | 0.275462199 |
| 0.32726422 | 1.926400337 | 0.054054405 | 0.27546911 |
| 0.22303943 | 1.926373629 | 0.054057738 | 0.27546911 |
| 3.387580145 | 1.926356179 | 0.054059915 | 0.27546911 |
| 0.332428478 | 1.925793548 | 0.054130157 | 0.27576842 |
| 0.291414475 | -1.925732421 | 0.054137793 | 0.27576842 |
| 0.335666558 | -1.925689555 | 0.054143149 | 0.27576842 |
| 0.116362061 | 1.925668462 | 0.054145784 | 0.27576842 |
| 0.164092835 | 1.925563728 | 0.054158871 | 0.275788411 |
| 0.163145512 | 1.925528487 | 0.054163276 | 0.275788411 |
| 0.050629458 | 1.92529458 | 0.054192515 | 0.275902741 |
| 0.348844998 | -1.925032364 | 0.054225309 | 0.276035136 |
| 0.225781208 | 1.92494148 | 0.05423668 | 0.276058453 |
| 0.34976779 | 1.924767019 | 0.054258512 | 0.276135007 |
| 0.211939831 | 1.924456791 | 0.054297352 | 0.276298089 |
| 0.343033394 | 1.924327034 | 0.054313604 | 0.276346204 |
| 0.432467524 | -1.924117069 | 0.054339911 | 0.276445458 |
| 0.868868061 | -1.92405874 | 0.054347221 | 0.276448056 |
| 0.924343081 | 1.92385163 | 0.054373184 | 0.276545522 |
| 0.466506316 | 1.923655692 | 0.054397755 | 0.276635889 |
| 0.164817016 | -1.923181651 | 0.054457241 | 0.276883522 |
| 0.282017707 | -1.923159116 | 0.05446007 | 0.276883522 |
| 1.00063364 | -1.922976431 | 0.05448301 | 0.276965519 |
| 0.320832408 | -1.922691017 | 0.054518866 | 0.277113144 |
| 0.101121937 | 1.922268656 | 0.054571962 | 0.277320278 |
| 0.103636779 | -1.922255564 | 0.054573608 | 0.277320278 |
| 0.137564011 | -1.922204115 | 0.054580079 | 0.277320278 |
| 0.132652864 | 1.922094332 | 0.054593889 | 0.277355785 |
| 0.120982012 | 1.921563334 | 0.054660726 | 0.277660644 |
| 0.321232066 | 1.920990435 | 0.054732913 | 0.277992604 |
| 0.544196896 | -1.920276717 | 0.054822956 | 0.278383114 |
| 0.247412874 | 1.920260862 | 0.054824957 | 0.278383114 |
| 0.082689485 | -1.920218227 | 0.05483034 | 0.278383114 |

| | | | |
| --- | --- | --- | --- |
| 0.222719675 | 1.920117248 | 0.054843091 | 0.278413085 |
| 0.229906389 | -1.92005685 | 0.054850719 | 0.278417045 |
| 0.481315873 | -1.919587079 | 0.054910077 | 0.278548037 |
| 0.481315873 | -1.919587079 | 0.054910077 | 0.278548037 |
| 0.481315873 | -1.919587079 | 0.054910077 | 0.278548037 |
| 0.481315873 | -1.919587079 | 0.054910077 | 0.278548037 |
| 0.474005978 | 1.919581517 | 0.054910781 | 0.278548037 |
| 0.227658893 | 1.919120495 | 0.054969086 | 0.278809021 |
| 0.07136258 | 1.918862331 | 0.055001759 | 0.278939942 |
| 0.176040377 | -1.918768053 | 0.055013695 | 0.278965676 |
| 0.362205522 | 1.918430694 | 0.055056422 | 0.279147527 |
| 0.657143346 | -1.918060376 | 0.055103356 | 0.279350654 |
| 0.237837812 | 1.917978624 | 0.055113722 | 0.27936837 |
| 0.682214941 | 1.917866324 | 0.055127963 | 0.279405726 |
| 0.139328204 | 1.917724384 | 0.055145968 | 0.279462143 |
| 0.228706202 | 1.917503631 | 0.05517398 | 0.279568696 |
| 0.759618288 | 1.917450323 | 0.055180746 | 0.279568696 |
| 0.265774846 | 1.917333768 | 0.055195543 | 0.279578697 |
| 0.317874444 | -1.91732644 | 0.055196473 | 0.279578697 |
| 0.225674252 | 1.916885041 | 0.055252538 | 0.279797341 |
| 0.24687565 | -1.916878234 | 0.055253403 | 0.279797341 |
| 0.205373877 | -1.916220622 | 0.05533702 | 0.280185871 |
| 0.536375792 | 1.915894496 | 0.055378526 | 0.280361116 |
| 0.179024362 | 1.915789062 | 0.055391951 | 0.280371802 |
| 3.387685344 | 1.915769601 | 0.055394429 | 0.280371802 |
| 0.366270873 | -1.915494512 | 0.055429468 | 0.28051423 |
| 0.533718689 | -1.915425168 | 0.055438304 | 0.280524028 |
| 0.364923079 | -1.915081787 | 0.055482074 | 0.280710573 |
| 0.257947517 | 1.914958994 | 0.055497733 | 0.280739894 |
| 0.094489237 | 1.914928057 | 0.055501679 | 0.280739894 |
| 0.150773161 | 1.91470149 | 0.055530583 | 0.280851158 |
| 0.216098608 | -1.91453888 | 0.055551336 | 0.280921173 |
| 1.107719419 | -1.914481526 | 0.055558657 | 0.280923255 |
| 0.242994095 | -1.914140764 | 0.055602172 | 0.281108321 |
| 0.33301122 | 1.914001302 | 0.055619989 | 0.281163438 |
| 0.106867597 | 1.913379579 | 0.055699477 | 0.281530249 |
| 0.07880088 | 1.913189482 | 0.0557238 | 0.281602187 |
| 0.166815981 | -1.913160087 | 0.055727561 | 0.281602187 |
| 0.134079715 | 1.913001446 | 0.055747867 | 0.281669789 |
| 0.277693801 | -1.912769767 | 0.055777533 | 0.28178466 |
| 0.872145138 | 1.912468891 | 0.055816079 | 0.281939865 |
| 0.214640857 | -1.912421723 | 0.055822124 | 0.281939865 |
| 0.183094066 | -1.911791604 | 0.055902929 | 0.282277131 |
| 0.132915068 | -1.911750119 | 0.055908253 | 0.282277131 |
| 0.526416785 | -1.911738619 | 0.055909728 | 0.282277131 |

| | | | |
|---|---|---|---|
| 1.325304413 | -1.911319698 | 0.055963509 | 0.282478803 |
| 0.641536709 | -1.911319238 | 0.055963568 | 0.282478803 |
| 0.150201213 | 1.911209449 | 0.05597767 | 0.28251491 |
| 0.522917738 | 1.910969574 | 0.056008491 | 0.282635377 |
| 0.223268796 | -1.910651803 | 0.056049342 | 0.282792783 |
| 0.148482278 | -1.91061874 | 0.056053594 | 0.282792783 |
| 0.299444172 | -1.910350234 | 0.056088134 | 0.282900516 |
| 0.142881595 | 1.910344555 | 0.056088865 | 0.282900516 |
| 0.256698921 | -1.909939045 | 0.056141062 | 0.283128665 |
| 0.102029413 | -1.90954879 | 0.056191334 | 0.283347049 |
| 3.387749662 | 1.909422956 | 0.056207552 | 0.283393681 |
| 0.47845916 | -1.909239988 | 0.05623114 | 0.283477457 |
| 0.311692431 | 1.909182914 | 0.0562385 | 0.28347941 |
| 0.232103841 | -1.908675295 | 0.056303992 | 0.283766808 |
| 0.207423738 | -1.908632825 | 0.056309474 | 0.283766808 |
| 0.625026676 | -1.90795149 | 0.056397486 | 0.284175114 |
| 0.800607673 | 1.907761398 | 0.056422062 | 0.284263718 |
| 0.787196064 | -1.907651742 | 0.056436243 | 0.284299933 |
| 0.261138 | -1.907405838 | 0.056468054 | 0.284424943 |
| 1.055030428 | -1.907320013 | 0.05647916 | 0.284445645 |
| 0.261020495 | -1.906948103 | 0.056527308 | 0.284652873 |
| 0.364019815 | -1.906777167 | 0.056549449 | 0.284729103 |
| 0.187732111 | -1.90656634 | 0.056576767 | 0.284831378 |
| 0.141156103 | 1.906358557 | 0.056603702 | 0.284905382 |
| 0.405547666 | 1.906344828 | 0.056605482 | 0.284905382 |
| 0.262112667 | -1.906258038 | 0.056616736 | 0.284926753 |
| 0.32864928 | 1.905994894 | 0.056650868 | 0.285063242 |
| 0.470565097 | -1.905870812 | 0.056666969 | 0.285108974 |
| 0.342492928 | 1.905319795 | 0.056738514 | 0.285433617 |
| 0.43499569 | -1.905117492 | 0.0567648 | 0.285530526 |
| 1.381242316 | -1.90492773 | 0.056789466 | 0.285619262 |
| 0.620683285 | -1.904466873 | 0.056849407 | 0.285885367 |
| 0.092024331 | 1.904209159 | 0.056882949 | 0.286018668 |
| 0.276824191 | -1.903968593 | 0.056914275 | 0.286140791 |
| 3.387812075 | 1.903352451 | 0.056994571 | 0.28647364 |
| 3.387812075 | 1.903352451 | 0.056994571 | 0.28647364 |
| 0.19856546 | 1.903259372 | 0.057006709 | 0.286499232 |
| 0.248019345 | -1.903174244 | 0.057017813 | 0.286519618 |
| 0.107117259 | 1.90306512 | 0.057032049 | 0.286555738 |
| 1.031969739 | -1.902847307 | 0.057060472 | 0.286663127 |
| 0.29421422 | -1.902583808 | 0.057094874 | 0.286800515 |
| 0.610002577 | -1.90251464 | 0.057103907 | 0.286810456 |
| 0.321566792 | -1.902397134 | 0.057119255 | 0.286834344 |
| 0.454130861 | 1.902348176 | 0.057125651 | 0.286834344 |
| 0.826886895 | 1.902316213 | 0.057129827 | 0.286834344 |

| | | | |
|---|---|---|---|
| 0.122817214 | 1.90207828 | 0.057160922 | 0.286955025 |
| 0.349055197 | -1.901921958 | 0.057181358 | 0.286975563 |
| 0.178923611 | 1.901915491 | 0.057182204 | 0.286975563 |
| 0.12121435 | -1.901885023 | 0.057186188 | 0.286975563 |
| 1.123793597 | 1.90154223 | 0.057231027 | 0.287165134 |
| 0.128876637 | -1.901205183 | 0.057275142 | 0.287351029 |
| 0.677093332 | 1.901034576 | 0.057297484 | 0.287407998 |
| 0.18180782 | -1.900964867 | 0.057306615 | 0.287407998 |
| 1.333330265 | 1.900889501 | 0.057316488 | 0.287407998 |
| 0.157769616 | 1.900805599 | 0.05732748 | 0.287407998 |
| 0.765176936 | -1.90080463 | 0.057327607 | 0.287407998 |
| 0.480503219 | 1.900794682 | 0.057328911 | 0.287407998 |
| 0.291672549 | -1.900658985 | 0.057346694 | 0.287461705 |
| 0.238421861 | -1.900417719 | 0.057378323 | 0.287584797 |
| 1.609547806 | 1.899604402 | 0.057485054 | 0.288071723 |
| 0.208077125 | -1.899551248 | 0.057492035 | 0.288071723 |
| 0.197468133 | -1.899486463 | 0.057500545 | 0.288071723 |
| 0.244306736 | -1.89946157 | 0.057503815 | 0.288071723 |
| 0.236137431 | -1.8993031 | 0.057524635 | 0.288140523 |
| 0.085458496 | 1.89922741 | 0.057534582 | 0.288154847 |
| 0.569056484 | -1.899079705 | 0.057553997 | 0.28821658 |
| 0.140726918 | -1.89886388 | 0.057582376 | 0.288297499 |
| 0.145669601 | -1.898848963 | 0.057584337 | 0.288297499 |
| 1.091776793 | -1.898717677 | 0.057601606 | 0.288348449 |
| 0.152882495 | 1.898570935 | 0.057620913 | 0.288409587 |
| 0.167289818 | -1.898436075 | 0.057638661 | 0.28846291 |
| 0.085868798 | 1.898233496 | 0.05766533 | 0.288553245 |
| 3.387865837 | 1.898191156 | 0.057670905 | 0.288553245 |
| 0.367187565 | 1.897996516 | 0.057696541 | 0.28864599 |
| 0.422891309 | -1.897657589 | 0.057741203 | 0.288833886 |
| 0.81912919 | 1.897469021 | 0.057766064 | 0.288922698 |
| 0.205829255 | -1.897312733 | 0.057786675 | 0.28899024 |
| 0.401810621 | 1.897232582 | 0.057797248 | 0.289007567 |
| 0.508268189 | -1.896960802 | 0.057833112 | 0.289124806 |
| 0.180544195 | -1.896947126 | 0.057834917 | 0.289124806 |
| 3.387880672 | 1.896777859 | 0.057857263 | 0.289200958 |
| 1.028380113 | -1.89657861 | 0.057883576 | 0.289267686 |
| 0.449485816 | 1.896531164 | 0.057889843 | 0.289267686 |
| 0.137416482 | 1.896515167 | 0.057891956 | 0.289267686 |
| 0.113410021 | 1.896369101 | 0.057911255 | 0.289328557 |
| 0.117986076 | -1.896307211 | 0.057919433 | 0.289333864 |
| 0.380520085 | 1.895897482 | 0.057973602 | 0.289568883 |
| 0.0996902 | -1.895632089 | 0.058008711 | 0.289698354 |
| 0.110935534 | -1.895593833 | 0.058013773 | 0.289698354 |
| 1.343059626 | 1.895496731 | 0.058026624 | 0.289726943 |

| | | | |
|---|---|---|---|
| 1.697397296 | 1.895302186 | 0.058052379 | 0.289765804 |
| 0.123950821 | 1.895272572 | 0.0580563 | 0.289765804 |
| 0.629455435 | -1.895252673 | 0.058058935 | 0.289765804 |
| 0.377821945 | 1.895222616 | 0.058062915 | 0.289765804 |
| 0.169142419 | -1.894680425 | 0.058134753 | 0.290088705 |
| 0.200338626 | -1.894318055 | 0.058182806 | 0.290292861 |
| 0.111709932 | 1.893016535 | 0.058355671 | 0.291119614 |
| 0.580545066 | -1.892819613 | 0.058381862 | 0.291214546 |
| 0.740653079 | -1.892448703 | 0.058431222 | 0.291396904 |
| 0.704898237 | 1.892437187 | 0.058432755 | 0.291396904 |
| 0.233787241 | -1.892321968 | 0.058448096 | 0.291437659 |
| 0.547954299 | 1.891656902 | 0.058536709 | 0.291835939 |
| 0.076969722 | -1.891614768 | 0.058542327 | 0.291835939 |
| 0.118370092 | -1.891556902 | 0.058550043 | 0.291838622 |
| 1.363708685 | -1.891383194 | 0.05857321 | 0.291918311 |
| 0.259101159 | 1.891213385 | 0.058595865 | 0.291995427 |
| 0.347486245 | -1.890695167 | 0.058665048 | 0.292304353 |
| 0.264055315 | -1.890577855 | 0.058680719 | 0.292317294 |
| 0.323044401 | 1.890568081 | 0.058682024 | 0.292317294 |
| 0.122397776 | 1.89046829 | 0.058695358 | 0.29234764 |
| 0.180440302 | -1.890414862 | 0.058702497 | 0.29234764 |
| 0.377083683 | 1.890164498 | 0.058735963 | 0.29247848 |
| 0.045409437 | 1.890104688 | 0.05874396 | 0.29248248 |
| 0.241983756 | 1.889916757 | 0.058769094 | 0.292571792 |
| 0.079470702 | 1.889857253 | 0.058777054 | 0.292575595 |
| 1.502882926 | -1.889768005 | 0.058788994 | 0.292599209 |
| 0.140267277 | -1.889599701 | 0.058811517 | 0.292675479 |
| 0.199712628 | 1.889308675 | 0.05885048 | 0.292833534 |
| 0.692737091 | -1.889220643 | 0.05886227 | 0.292856359 |
| 0.129921016 | -1.889088102 | 0.058880024 | 0.29290885 |
| 0.733816908 | 1.888998349 | 0.05889205 | 0.292932832 |
| 0.266116943 | -1.888865377 | 0.05890987 | 0.292972356 |
| 0.417082257 | 1.888831521 | 0.058914408 | 0.292972356 |
| 0.161773917 | -1.888351966 | 0.058978715 | 0.293256281 |
| 0.779949089 | -1.888139332 | 0.059007248 | 0.293362275 |
| 0.20872895 | -1.88800294 | 0.059025556 | 0.293417416 |
| 0.198341464 | -1.887828437 | 0.059048986 | 0.293476872 |
| 0.60652582 | 1.887806349 | 0.059051953 | 0.293476872 |
| 0.698635692 | -1.886960636 | 0.05916562 | 0.294005841 |
| 0.60263099 | -1.886810151 | 0.059185865 | 0.294070501 |
| 0.251939999 | -1.886390978 | 0.059242287 | 0.294314873 |
| 0.207836611 | -1.886316066 | 0.059252376 | 0.294329027 |
| 0.303980659 | -1.886073203 | 0.059285091 | 0.294427666 |
| 0.322240122 | 1.886061141 | 0.059286716 | 0.294427666 |
| 0.330578799 | -1.885942521 | 0.059302701 | 0.29447108 |

| | | | |
|---|---|---|---|
| 0.358484929 | -1.885853505 | 0.059314698 | 0.294472175 |
| 1.26736257 | 1.885833415 | 0.059317406 | 0.294472175 |
| 1.824126856 | -1.885756635 | 0.059327757 | 0.294487602 |
| 1.734797371 | 1.885670696 | 0.059339344 | 0.294509144 |
| 0.121932423 | -1.885617006 | 0.059346584 | 0.294509144 |
| 1.513232767 | -1.885549767 | 0.059355652 | 0.294518196 |
| 0.394154874 | -1.885100673 | 0.059416247 | 0.294755064 |
| 0.155405891 | 1.885088515 | 0.059417888 | 0.294755064 |
| 0.110142117 | 1.884828032 | 0.059453059 | 0.294893556 |
| 0.150158688 | 1.884672785 | 0.059474029 | 0.294960278 |
| 0.538976317 | -1.884621035 | 0.05948102 | 0.294960278 |
| 0.133583882 | -1.8844386 | 0.059505673 | 0.295046542 |
| 0.878259409 | -1.884128383 | 0.059547612 | 0.295218486 |
| 0.069926093 | 1.884048986 | 0.05955835 | 0.29523572 |
| 0.706642534 | 1.883944885 | 0.059572431 | 0.295266388 |
| 0.268797972 | -1.88389588 | 0.059579061 | 0.295266388 |
| 0.242281576 | 1.883448792 | 0.059639573 | 0.295530259 |
| 0.095301953 | -1.883208935 | 0.059672059 | 0.295655199 |
| 0.142496081 | -1.88300927 | 0.059699112 | 0.295753197 |
| 0.129995839 | -1.882726263 | 0.059737474 | 0.295903582 |
| 0.185194914 | -1.882677964 | 0.059744024 | 0.295903582 |
| 0.88876827 | -1.882492582 | 0.059769166 | 0.295992053 |
| 0.358649951 | -1.882310508 | 0.059793869 | 0.296028998 |
| 0.090504492 | -1.882274607 | 0.05979874 | 0.296028998 |
| 0.072873055 | 1.882214412 | 0.05980691 | 0.296028998 |
| 0.149506025 | 1.882180779 | 0.059811475 | 0.296028998 |
| 0.095973596 | 1.882169311 | 0.059813031 | 0.296028998 |
| 0.347422217 | -1.881780367 | 0.059865843 | 0.296239485 |
| 0.196990991 | 1.881748785 | 0.059870133 | 0.296239485 |
| 0.131323076 | 1.881563346 | 0.059895327 | 0.296296563 |
| 0.201259262 | -1.881556604 | 0.059896243 | 0.296296563 |
| 0.568411454 | -1.881420279 | 0.05991477 | 0.296352158 |
| 1.846136737 | 1.881209123 | 0.059943477 | 0.296458082 |
| 0.067862325 | 1.88092142 | 0.059982609 | 0.296615533 |
| 0.335013816 | -1.880741371 | 0.060007109 | 0.296700601 |
| 0.362752084 | -1.880425352 | 0.060050131 | 0.296877216 |
| 0.150101924 | 1.880337334 | 0.060062118 | 0.296900377 |
| 0.155216155 | -1.880256846 | 0.060073082 | 0.296918472 |
| 0.300560108 | 1.880085103 | 0.06009648 | 0.296989922 |
| 0.214321561 | -1.880043523 | 0.060102147 | 0.296989922 |
| 0.182977756 | -1.879844691 | 0.060129248 | 0.297087732 |
| 0.567655115 | 1.87976618 | 0.060139952 | 0.297104514 |
| 0.268526198 | -1.879567721 | 0.060167016 | 0.297202106 |
| 0.554070856 | -1.879414362 | 0.060187937 | 0.29725529 |
| 0.326085231 | 1.879381614 | 0.060192405 | 0.29725529 |

| | | | |
|---|---|---|---|
| 1.049553514 | -1.879244037 | 0.060211179 | 0.297311893 |
| 0.18176095 | 1.879123644 | 0.060227612 | 0.297356924 |
| 0.321585624 | 1.878730768 | 0.060281264 | 0.29756876 |
| 0.103752659 | -1.878702282 | 0.060285156 | 0.29756876 |
| 2.304063196 | 1.87863549 | 0.060294282 | 0.297577677 |
| 0.22551555 | 1.878362483 | 0.060331594 | 0.297725689 |
| 0.516235311 | -1.878133938 | 0.060362845 | 0.297830158 |
| 0.128719876 | 1.878100526 | 0.060367414 | 0.297830158 |
| 0.10973883 | 1.877964786 | 0.060385982 | 0.29788562 |
| 0.461091195 | 1.877695165 | 0.060422878 | 0.298031468 |
| 0.33459605 | -1.877277699 | 0.060480043 | 0.298277243 |
| 0.355806253 | 1.877119104 | 0.060501772 | 0.298348215 |
| 0.331295943 | 1.876829152 | 0.060541514 | 0.298485316 |
| 0.151445757 | 1.876809143 | 0.060544257 | 0.298485316 |
| 0.512702787 | -1.876751725 | 0.06055213 | 0.298486446 |
| 0.409428611 | 1.876700391 | 0.060559169 | 0.298486446 |
| 0.227284501 | 1.876570574 | 0.060576974 | 0.298538011 |
| 0.415899813 | 1.876120479 | 0.060638738 | 0.298806184 |
| 0.220543552 | -1.875926197 | 0.060665415 | 0.29890141 |
| 0.071843982 | 1.875846159 | 0.060676408 | 0.298919348 |
| 0.208746172 | 1.875518044 | 0.060721489 | 0.2991052 |
| 0.273960774 | -1.875458902 | 0.060729618 | 0.299109003 |
| 0.412553867 | 1.87493501 | 0.060801665 | 0.299413778 |
| 0.771105922 | 1.874862956 | 0.060811579 | 0.299413778 |
| 0.088615797 | -1.874848338 | 0.060813591 | 0.299413778 |
| 0.114809386 | 1.874353628 | 0.060881701 | 0.29971282 |
| 0.201045016 | -1.87403301 | 0.060925875 | 0.299893976 |
| 0.343520405 | -1.873969478 | 0.060934632 | 0.299900772 |
| 0.45245786 | -1.873823159 | 0.060954803 | 0.299963737 |
| 1.453164492 | -1.873766781 | 0.060962577 | 0.299965685 |
| 0.825104617 | -1.873680016 | 0.060974542 | 0.299968349 |
| 1.856166001 | -1.873609535 | 0.060984263 | 0.299968349 |
| 0.72728657 | 1.873602365 | 0.060985252 | 0.299968349 |
| 0.22915212 | -1.873411302 | 0.06101161 | 0.300044066 |
| 0.189448491 | -1.873383804 | 0.061015405 | 0.300044066 |
| 1.789756436 | 1.873300174 | 0.061026946 | 0.300057303 |
| 0.261987503 | 1.873257346 | 0.061032857 | 0.300057303 |
| 0.417395791 | -1.873175465 | 0.061044159 | 0.300076584 |
| 0.215319255 | 1.872897681 | 0.061082516 | 0.300228834 |
| 0.120492618 | -1.872719227 | 0.061107167 | 0.300262024 |
| 0.302394337 | -1.872704404 | 0.061109215 | 0.300262024 |
| 0.260690189 | -1.872652191 | 0.061116429 | 0.300262024 |
| 0.14059592 | -1.872634974 | 0.061118808 | 0.300262024 |
| 0.174185042 | 1.87252594 | 0.061133877 | 0.300299765 |
| 0.164683086 | 1.871976117 | 0.061209908 | 0.300636921 |

| | | | |
|---|---|---|---|
| 0.432688269 | -1.871796483 | 0.061234765 | 0.300722681 |
| 1.749922658 | -1.871531902 | 0.061271392 | 0.300866216 |
| 0.76604118 | -1.871400731 | 0.061289558 | 0.300919072 |
| 0.151420909 | 1.871312071 | 0.061301838 | 0.300943026 |
| 0.123935054 | -1.871213536 | 0.061315489 | 0.300969329 |
| 0.235465868 | 1.871166538 | 0.061322001 | 0.300969329 |
| 0.100455611 | -1.871010834 | 0.061343579 | 0.301027089 |
| 0.499165804 | -1.870974776 | 0.061348577 | 0.301027089 |
| 0.17745084 | -1.870883862 | 0.06136118 | 0.301052597 |
| 0.498595123 | 1.870731615 | 0.06138229 | 0.301119831 |
| 0.279922891 | -1.870457291 | 0.061420343 | 0.301270152 |
| 0.579729238 | 1.870375687 | 0.061431666 | 0.301289345 |
| 1.014821805 | -1.870302491 | 0.061441824 | 0.301297411 |
| 0.182915041 | -1.870257044 | 0.061448132 | 0.301297411 |
| 1.727379922 | 1.8701109 | 0.061468419 | 0.301360544 |
| 0.083676626 | 1.869800761 | 0.061511491 | 0.301535349 |
| 0.09550025 | -1.869481997 | 0.061555786 | 0.301716112 |
| 0.316139606 | -1.868902512 | 0.061636379 | 0.302074721 |
| 0.505557032 | -1.868787159 | 0.061652432 | 0.302096696 |
| 0.571063161 | 1.868763515 | 0.061655723 | 0.302096696 |
| 0.145040046 | -1.868705434 | 0.061663808 | 0.302099902 |
| 1.028352081 | -1.868360972 | 0.061711773 | 0.302262801 |
| 0.252217497 | 1.868359872 | 0.061711926 | 0.302262801 |
| 0.354535257 | 1.868130837 | 0.061743836 | 0.302382666 |
| 0.385447245 | 1.868017625 | 0.061759614 | 0.302423509 |
| 0.086742544 | -1.867788041 | 0.061791621 | 0.302511899 |
| 1.077272904 | 1.86778141 | 0.061792546 | 0.302511899 |
| 0.345318346 | 1.867578691 | 0.061820819 | 0.302613876 |
| 0.722916122 | -1.867383219 | 0.061848092 | 0.302710931 |
| 0.457928478 | 1.867097817 | 0.061887929 | 0.302869454 |
| 0.312417809 | -1.866932038 | 0.061911079 | 0.302946282 |
| 1.145304308 | -1.866793045 | 0.061930494 | 0.303004817 |
| 1.355445573 | -1.866707537 | 0.061942441 | 0.303026802 |
| 0.250015998 | 1.866355078 | 0.061991704 | 0.303200466 |
| 0.115435632 | 1.866346848 | 0.061992854 | 0.303200466 |
| 0.238530479 | 1.86627853 | 0.062002407 | 0.303210713 |
| 0.172052152 | 1.866188911 | 0.06201494 | 0.303235529 |
| 0.196880373 | -1.866126437 | 0.062023678 | 0.303241787 |
| 0.286292989 | -1.866058071 | 0.062033241 | 0.303252077 |
| 0.220922488 | -1.865939699 | 0.062049803 | 0.30329657 |
| 0.128371436 | -1.865576661 | 0.062100617 | 0.303508463 |
| 1.764420028 | -1.865218603 | 0.062150769 | 0.303717063 |
| 0.352595989 | -1.86472842 | 0.062219481 | 0.304016303 |
| 0.527434457 | -1.864416731 | 0.062263205 | 0.304181982 |
| 0.558027996 | 1.864380057 | 0.062268351 | 0.304181982 |

| | | | |
|---|---|---|---|
| 0.114180794 | 1.864064505 | 0.062312646 | 0.304341598 |
| 0.143805313 | 1.864040643 | 0.062315997 | 0.304341598 |
| 0.256645821 | 1.86396644 | 0.062326417 | 0.304353622 |
| 0.82547361 | 1.863916507 | 0.06233343 | 0.304353622 |
| 0.095583361 | 1.863781259 | 0.062352429 | 0.304409827 |
| 0.350782147 | -1.863702173 | 0.06236354 | 0.30442752 |
| 0.280794659 | -1.863582321 | 0.062380382 | 0.304473179 |
| 0.231987726 | -1.86293609 | 0.062471258 | 0.30483957 |
| 0.201398364 | -1.862923094 | 0.062473087 | 0.30483957 |
| 0.19102706 | -1.862888599 | 0.062477941 | 0.30483957 |
| 0.444209977 | -1.862675797 | 0.062507893 | 0.304944188 |
| 0.652698772 | 1.862629695 | 0.062514383 | 0.304944188 |
| 0.141632024 | 1.862011417 | 0.062601481 | 0.305332415 |
| 0.122858318 | 1.861731853 | 0.062640896 | 0.305488013 |
| 0.403295308 | -1.861092601 | 0.062731101 | 0.305869086 |
| 0.248023327 | 1.861071487 | 0.062734082 | 0.305869086 |
| 0.130046447 | 1.861006629 | 0.062743241 | 0.30587706 |
| 0.204373369 | 1.860733592 | 0.062781808 | 0.305975587 |
| 0.603588354 | 1.860732834 | 0.062781915 | 0.305975587 |
| 0.552893213 | -1.860703722 | 0.062786028 | 0.305975587 |
| 0.325695676 | -1.860638355 | 0.062795265 | 0.305983925 |
| 0.162008785 | -1.860448768 | 0.06282206 | 0.306042413 |
| 0.632872574 | 1.860446916 | 0.062822322 | 0.306042413 |
| 0.544899646 | -1.860248014 | 0.062850445 | 0.306142732 |
| 0.313317528 | 1.859925451 | 0.062896074 | 0.306328291 |
| 0.497179211 | -1.859768492 | 0.062918287 | 0.306399774 |
| 0.305529426 | -1.859704474 | 0.062927349 | 0.306407203 |
| 1.444317343 | 1.859351806 | 0.062977288 | 0.306613649 |
| 0.106732533 | 1.859016908 | 0.063024742 | 0.306772084 |
| 0.19325788 | 1.859015648 | 0.06302492 | 0.306772084 |
| 0.111439048 | 1.858863277 | 0.063046521 | 0.306840487 |
| 0.723004677 | 1.85867214 | 0.063073625 | 0.30693566 |
| 1.423946307 | -1.858579385 | 0.063086781 | 0.306962944 |
| 0.736546238 | -1.858454196 | 0.063104542 | 0.307012621 |
| 1.882820589 | -1.858384746 | 0.063114397 | 0.307023827 |
| 0.172834053 | -1.858078994 | 0.063157797 | 0.307198196 |
| 0.464153242 | 1.857976314 | 0.063172378 | 0.307232362 |
| 1.034181056 | -1.857912488 | 0.063181443 | 0.307234778 |
| 0.468962743 | 1.857866407 | 0.063187988 | 0.307234778 |
| 0.315568989 | -1.857697488 | 0.063211985 | 0.307314708 |
| 1.607379537 | -1.857624063 | 0.063222419 | 0.307328684 |
| 0.130233723 | 1.857518807 | 0.063237378 | 0.307364652 |
| 0.138046862 | -1.857437294 | 0.063248965 | 0.307384222 |
| 0.971228541 | 1.856996076 | 0.063311712 | 0.307652396 |
| 0.489358233 | 1.856863069 | 0.063330638 | 0.307707586 |

| | | | |
|---|---|---|---|
| 0.138225307 | 1.856741879 | 0.063347886 | 0.307754613 |
| 1.016681155 | -1.85626928 | 0.063415185 | 0.307999966 |
| 0.557501425 | -1.856266963 | 0.063415516 | 0.307999966 |
| 0.565789996 | -1.856190974 | 0.063426342 | 0.307999966 |
| 0.174771247 | -1.85617449 | 0.063428691 | 0.307999966 |
| 1.008056016 | -1.856044776 | 0.063447176 | 0.30803639 |
| 0.238071238 | 1.85601553 | 0.063451344 | 0.30803639 |
| 0.156181253 | -1.855899149 | 0.063467934 | 0.308080142 |
| 0.407164158 | -1.855689194 | 0.063497872 | 0.308188669 |
| 0.15070805 | 1.855283936 | 0.063555691 | 0.308432475 |
| 0.213028135 | -1.855117699 | 0.063579421 | 0.308510812 |
| 0.60037749 | -1.85501816 | 0.063593633 | 0.308542953 |
| 0.1165341 | -1.854902101 | 0.063610208 | 0.308586545 |
| 0.259165647 | 1.854827052 | 0.063620928 | 0.308601727 |
| 0.330266091 | 1.85414533 | 0.063718371 | 0.30903752 |
| 0.10029162 | 1.853898176 | 0.063753729 | 0.309172127 |
| 0.128754665 | 1.853770249 | 0.063772037 | 0.309224027 |
| 0.460227534 | -1.853222583 | 0.063850462 | 0.309567385 |
| 0.261349894 | 1.853097253 | 0.06386842 | 0.309617532 |
| 0.165890162 | -1.852895151 | 0.063897388 | 0.309712789 |
| 0.354191475 | -1.852853879 | 0.063903305 | 0.309712789 |
| 0.129251654 | 1.852782105 | 0.063913596 | 0.309725744 |
| 0.417486655 | 1.85249294 | 0.06395507 | 0.309837194 |
| 0.123731351 | 1.852467674 | 0.063958695 | 0.309837194 |
| 0.194099196 | -1.852462371 | 0.063959456 | 0.309837194 |
| 0.163570334 | -1.852033854 | 0.064020962 | 0.310071672 |
| 0.207185759 | 1.852018879 | 0.064023112 | 0.310071672 |
| 0.309287608 | -1.851805376 | 0.064053775 | 0.310097248 |
| 0.155329173 | -1.851791817 | 0.064055723 | 0.310097248 |
| 0.310281981 | -1.851745466 | 0.064062382 | 0.310097248 |
| 0.197243607 | 1.851737067 | 0.064063589 | 0.310097248 |
| 0.135591637 | -1.85171661 | 0.064066528 | 0.310097248 |
| 0.261045833 | -1.851497886 | 0.064097959 | 0.310212451 |
| 0.409426895 | 1.851396397 | 0.064112547 | 0.310246124 |
| 0.279582021 | 1.851315232 | 0.064124216 | 0.310265664 |
| 0.143978397 | 1.85122099 | 0.064137767 | 0.310294305 |
| 0.127676037 | 1.85101152 | 0.064167896 | 0.31040313 |
| 0.320845134 | -1.85090051 | 0.064183867 | 0.310407917 |
| 0.152672912 | 1.850898514 | 0.064184155 | 0.310407917 |
| 0.235976486 | 1.850345412 | 0.064263781 | 0.310752998 |
| 0.181779184 | 1.850296726 | 0.064270794 | 0.310752998 |
| 0.147456962 | -1.850178967 | 0.064287759 | 0.310798064 |
| 0.422207053 | -1.850036302 | 0.064308318 | 0.310860489 |
| 1.539901017 | 1.84952371 | 0.064382227 | 0.311180766 |
| 0.303314596 | -1.849386299 | 0.064402052 | 0.311211014 |

| | | | |
|---|---|---|---|
| 0.381616103 | -1.849374226 | 0.064403794 | 0.311211014 |
| 0.426030777 | 1.849140639 | 0.064437507 | 0.31133692 |
| 0.064282925 | -1.849079096 | 0.064446392 | 0.311342849 |
| 0.283361779 | -1.848869375 | 0.064476677 | 0.311452148 |
| 0.194009471 | -1.848704921 | 0.064500433 | 0.311529887 |
| 0.284909664 | -1.84827729 | 0.064562239 | 0.311791368 |
| 0.649936832 | -1.848094638 | 0.064588653 | 0.311881885 |
| 0.509315424 | 1.847836853 | 0.064625948 | 0.311981965 |
| 0.328499968 | -1.847798762 | 0.06463146 | 0.311981965 |
| 0.158439086 | 1.847792273 | 0.064632399 | 0.311981965 |
| 0.103397008 | 1.8476662 | 0.064650646 | 0.312032999 |
| 0.361210915 | -1.847419506 | 0.064686364 | 0.312168333 |
| 0.946114941 | 1.847290438 | 0.064705058 | 0.312221487 |
| 0.115229164 | 1.847173678 | 0.064721973 | 0.312266047 |
| 0.082408211 | 1.846878758 | 0.064764714 | 0.312435185 |
| 0.132808542 | -1.846661854 | 0.064796164 | 0.312549818 |
| 0.426722033 | 1.846147829 | 0.064870744 | 0.312872443 |
| 1.836956974 | 1.845986754 | 0.064894129 | 0.312920568 |
| 0.246998148 | -1.845973078 | 0.064896115 | 0.312920568 |
| 0.148073128 | -1.84586641 | 0.064911605 | 0.312958145 |
| 0.383966063 | -1.845783749 | 0.064923611 | 0.312974513 |
| 0.543630758 | 1.845689178 | 0.064937349 | 0.312974513 |
| 0.910107312 | -1.845684059 | 0.064938093 | 0.312974513 |
| 0.100400496 | 1.845513178 | 0.064962923 | 0.313057075 |
| 1.080365797 | -1.845245943 | 0.06500177 | 0.313178506 |
| 0.1372991 | -1.845233857 | 0.065003527 | 0.313178506 |
| 0.18095898 | -1.844998943 | 0.065037692 | 0.313305983 |
| 0.215430148 | -1.844838367 | 0.065061054 | 0.313381394 |
| 0.235859911 | -1.84456361 | 0.065101045 | 0.313536872 |
| 0.328374167 | -1.844372343 | 0.065128895 | 0.31359697 |
| 0.190538052 | -1.844371972 | 0.065128949 | 0.31359697 |
| 0.329261536 | -1.84415486 | 0.065160575 | 0.313712095 |
| 0.517731004 | 1.843831115 | 0.065207757 | 0.313875236 |
| 0.100454729 | 1.843797813 | 0.065212612 | 0.313875236 |
| 0.35387985 | -1.84376346 | 0.06521762 | 0.313875236 |
| 0.385215868 | 1.843587715 | 0.065243248 | 0.313961412 |
| 0.095222637 | -1.843134935 | 0.065309312 | 0.31424213 |
| 0.172892119 | 1.842705554 | 0.065372013 | 0.314506602 |
| 0.21815769 | 1.842482774 | 0.065404564 | 0.314625977 |
| 1.776201882 | 1.842258322 | 0.065437373 | 0.314746565 |
| 0.746122591 | -1.842203738 | 0.065445354 | 0.314747717 |
| 0.27137193 | -1.84210999 | 0.065459063 | 0.314776414 |
| 0.110772049 | 1.841127038 | 0.065602944 | 0.315430997 |
| 0.25379835 | -1.840961545 | 0.065627194 | 0.315456509 |
| 0.188488697 | -1.840941618 | 0.065630115 | 0.315456509 |

| | | | |
| --- | --- | --- | --- |
| 0.134471241 | 1.840931985 | 0.065631527 | 0.315456509 |
| 0.243608933 | 1.8401983 | 0.065739129 | 0.315936351 |
| 0.632064316 | 1.840017936 | 0.065765604 | 0.31602623 |
| 0.078079815 | -1.839857872 | 0.065789106 | 0.316101806 |
| 0.16438724 | -1.839739797 | 0.065806448 | 0.316147767 |
| 0.22822535 | -1.839578283 | 0.065830175 | 0.316224393 |
| 0.862714896 | 1.839153823 | 0.065892564 | 0.316395168 |
| 0.318581853 | 1.839135248 | 0.065895296 | 0.316395168 |
| 0.116475897 | -1.839126238 | 0.065896621 | 0.316395168 |
| 1.445144542 | 1.839109378 | 0.0658991 | 0.316395168 |
| 0.288640666 | -1.839071735 | 0.065904636 | 0.316395168 |
| 0.13398707 | 1.838912846 | 0.065928006 | 0.316469996 |
| 0.180752905 | 1.838581466 | 0.065976769 | 0.316585673 |
| 0.102081424 | 1.838577654 | 0.06597733 | 0.316585673 |
| 0.247748956 | 1.838560453 | 0.065979862 | 0.316585673 |
| 0.235990421 | 1.838537438 | 0.06598325 | 0.316585673 |
| 0.145211669 | -1.838392206 | 0.066004633 | 0.316637413 |
| 0.261634222 | 1.838358407 | 0.06600961 | 0.316637413 |
| 0.310383678 | -1.837597628 | 0.066121719 | 0.317137765 |
| 0.766095225 | -1.837512865 | 0.066134219 | 0.317140152 |
| 0.218578121 | -1.837488473 | 0.066137817 | 0.317140152 |
| 0.71322383 | 1.836867838 | 0.066229408 | 0.317523564 |
| 0.23644387 | -1.836840844 | 0.066233394 | 0.317523564 |
| 0.964705551 | -1.836757061 | 0.066245767 | 0.317545439 |
| 0.495887806 | -1.836511736 | 0.066282008 | 0.317681702 |
| 0.33314956 | 1.83603422 | 0.066352596 | 0.317982536 |
| 1.348890435 | 1.835699385 | 0.066402129 | 0.318182411 |
| 1.03131636 | 1.834834707 | 0.066530184 | 0.31871172 |
| 0.674913233 | -1.834832879 | 0.066530455 | 0.31871172 |
| 0.263765554 | -1.834794742 | 0.066536108 | 0.31871172 |
| 0.775486704 | -1.834541043 | 0.066573721 | 0.318828265 |
| 0.118381849 | 1.834524854 | 0.066576122 | 0.318828265 |
| 0.906415448 | 1.834425522 | 0.066590854 | 0.318861258 |
| 1.293222437 | -1.834322753 | 0.066606099 | 0.318874587 |
| 1.304038119 | 1.834285169 | 0.066611675 | 0.318874587 |
| 0.073408821 | 1.834248155 | 0.066617166 | 0.318874587 |
| 1.860330811 | 1.833952567 | 0.066661035 | 0.319047013 |
| 0.227540326 | 1.833824021 | 0.066680121 | 0.319091524 |
| 0.098049218 | -1.833784215 | 0.066686032 | 0.319091524 |
| 0.307796935 | 1.833581307 | 0.066716169 | 0.319198165 |
| 0.11991738 | -1.833281739 | 0.066760684 | 0.319373559 |
| 0.356217486 | 1.833219522 | 0.066769932 | 0.319380222 |
| 1.022577697 | -1.833084903 | 0.066789946 | 0.319438374 |
| 0.494829006 | 1.833025199 | 0.066798824 | 0.319443257 |
| 0.07800647 | -1.83283069 | 0.066827754 | 0.31954402 |

| | | | |
|---|---|---|---|
| 0.716264413 | -1.832614162 | 0.066859971 | 0.319660475 |
| 0.324589787 | 1.832552378 | 0.066869166 | 0.319666848 |
| 0.405196294 | 1.832278581 | 0.066909927 | 0.3198241 |
| 0.50331685 | -1.832173416 | 0.066925588 | 0.319861357 |
| 0.130130607 | -1.832090129 | 0.066937994 | 0.319870311 |
| 0.136584138 | -1.832055204 | 0.066943196 | 0.319870311 |
| 0.19257707 | 1.831671189 | 0.067000424 | 0.320106136 |
| 0.13904313 | 1.831525092 | 0.067022206 | 0.320172583 |
| 0.342303257 | -1.831319207 | 0.067052912 | 0.32028164 |
| 0.142771819 | 1.830813745 | 0.067128348 | 0.320604296 |
| 0.739461552 | 1.830398984 | 0.0671903 | 0.320862485 |
| 0.099740889 | 1.830303706 | 0.067204538 | 0.320880054 |
| 0.331242647 | -1.830268744 | 0.067209763 | 0.320880054 |
| 1.131956516 | -1.829953034 | 0.067256962 | 0.321035724 |
| 1.332956661 | 1.829945019 | 0.067258161 | 0.321035724 |
| 0.39489868 | -1.829883405 | 0.067267376 | 0.321042018 |
| 0.252231359 | -1.82969685 | 0.067295282 | 0.32113751 |
| 0.587263432 | 1.82950723 | 0.067323657 | 0.321235214 |
| 0.163533952 | -1.829412704 | 0.067337806 | 0.321265022 |
| 0.10984965 | 1.828787326 | 0.067431474 | 0.321674162 |
| 0.093835066 | -1.828608771 | 0.067458238 | 0.321721367 |
| 0.128973575 | -1.828589201 | 0.067461172 | 0.321721367 |
| 0.288535691 | 1.828562943 | 0.067465108 | 0.321721367 |
| 0.250109804 | 1.828217868 | 0.06751686 | 0.321906725 |
| 0.330986758 | 1.828198189 | 0.067519813 | 0.321906725 |
| 0.176132931 | -1.828105269 | 0.067533754 | 0.3219151 |
| 0.144886608 | -1.828080942 | 0.067537405 | 0.3219151 |
| 0.08974398 | -1.827888072 | 0.067566352 | 0.321988563 |
| 0.208776501 | -1.827872721 | 0.067568656 | 0.321988563 |
| 0.39173267 | -1.827712237 | 0.067592751 | 0.322014493 |
| 0.1462969 | -1.827678948 | 0.067597749 | 0.322014493 |
| 0.476923492 | -1.827678228 | 0.067597858 | 0.322014493 |
| 0.542458837 | 1.82742299 | 0.067636195 | 0.322127811 |
| 0.320739449 | 1.827414364 | 0.067637491 | 0.322127811 |
| 1.748160667 | -1.82719492 | 0.067670467 | 0.322247115 |
| 0.697777606 | 1.827012391 | 0.067697906 | 0.322340025 |
| 0.29379124 | -1.826597078 | 0.067760373 | 0.322490638 |
| 0.36459043 | -1.826553079 | 0.067766994 | 0.322490638 |
| 0.30203076 | -1.826543545 | 0.067768428 | 0.322490638 |
| 0.634304607 | 1.826543093 | 0.067768496 | 0.322490638 |
| 1.142533949 | 1.826538437 | 0.067769197 | 0.322490638 |
| 0.4124848 | -1.826420335 | 0.067786971 | 0.322537469 |
| 0.184759632 | -1.826083083 | 0.067837748 | 0.322741301 |
| 0.392659768 | 1.82541044 | 0.067939115 | 0.323176907 |
| 0.360886474 | 1.825275209 | 0.067959509 | 0.323176907 |

| | | | |
|---|---|---|---|
| 0.10183762 | -1.825238257 | 0.067965083 | 0.323176907 |
| 0.348839227 | 1.825217674 | 0.067968188 | 0.323176907 |
| 1.397804404 | -1.825211941 | 0.067969052 | 0.323176907 |
| 0.761748548 | 1.825065298 | 0.067991176 | 0.323244299 |
| 0.284645666 | -1.824974299 | 0.068004908 | 0.323271781 |
| 0.223669441 | 1.824806347 | 0.068030258 | 0.32335448 |
| 0.105929163 | 1.824589841 | 0.068062948 | 0.323462131 |
| 0.468288358 | 1.824550971 | 0.068068818 | 0.323462131 |
| 0.279494976 | -1.824430452 | 0.068087022 | 0.323510825 |
| 0.451111248 | -1.824275821 | 0.068110384 | 0.323580382 |
| 1.419854599 | 1.824218156 | 0.068119098 | 0.323580382 |
| 1.903249663 | 1.82417555 | 0.068125537 | 0.323580382 |
| 0.316206337 | 1.823912563 | 0.068165292 | 0.323731392 |
| 0.286587072 | -1.823765257 | 0.068187569 | 0.323799365 |
| 0.24469717 | 1.823638605 | 0.068206726 | 0.323852514 |
| 0.124285846 | 1.823555936 | 0.068219233 | 0.323874076 |
| 0.993795618 | 1.823478686 | 0.068230922 | 0.32389175 |
| 0.075763656 | 1.823359682 | 0.068248932 | 0.323939423 |
| 0.196206547 | -1.823184262 | 0.068275488 | 0.324027639 |
| 0.271400962 | -1.822943051 | 0.068312017 | 0.324163162 |
| 0.083987364 | 1.822886766 | 0.068320543 | 0.324165787 |
| 0.386281416 | -1.822581277 | 0.068366833 | 0.324347575 |
| 0.365494829 | 1.822520118 | 0.068376104 | 0.324353709 |
| 0.583213878 | -1.822453978 | 0.068386131 | 0.324363428 |
| 0.423941829 | -1.822066227 | 0.068444937 | 0.324590688 |
| 0.244449746 | -1.822032784 | 0.068450011 | 0.324590688 |
| 0.313408717 | 1.821890155 | 0.068471654 | 0.324655455 |
| 0.53651946 | 1.821753718 | 0.068492363 | 0.324715777 |
| 0.148690519 | 1.821649564 | 0.068508175 | 0.324752873 |
| 0.11700736 | 1.82144903 | 0.068538628 | 0.324859354 |
| 0.198609326 | 1.820354948 | 0.068704968 | 0.325609816 |
| 0.138633574 | -1.820225183 | 0.06872472 | 0.32566546 |
| 0.106963584 | -1.81999251 | 0.068760146 | 0.325765488 |
| 0.287202251 | 1.819981298 | 0.068761853 | 0.325765488 |
| 0.194862018 | -1.819863374 | 0.068779814 | 0.325779644 |
| 0.133548561 | -1.819856465 | 0.068780866 | 0.325779644 |
| 0.236683866 | -1.819687266 | 0.068806644 | 0.325863776 |
| 0.080670311 | 1.819598444 | 0.068820179 | 0.325889918 |
| 0.138293844 | -1.819391427 | 0.068851734 | 0.326001373 |
| 1.024522105 | 1.819286731 | 0.068867697 | 0.326022206 |
| 0.482433146 | -1.81925739 | 0.068872171 | 0.326022206 |
| 0.328391003 | -1.819141551 | 0.068889837 | 0.32606787 |
| 0.882314023 | -1.819086237 | 0.068898274 | 0.326069845 |
| 0.381748212 | -1.818716971 | 0.068954621 | 0.326298532 |
| 0.100319605 | 1.81860654 | 0.068971479 | 0.326340324 |

| | | | |
|---:|---:|---:|---:|
| 0.47333519 | -1.818515139 | 0.068985435 | 0.326368375 |
| 0.413083793 | -1.818117273 | 0.069046211 | 0.326598607 |
| 1.713682465 | -1.818091391 | 0.069050166 | 0.326598607 |
| 0.08481765 | -1.81797134 | 0.069068513 | 0.326647391 |
| 0.374711745 | 1.817643858 | 0.069118584 | 0.326846171 |
| 0.302150807 | -1.817440991 | 0.069149616 | 0.326954889 |
| 0.200723559 | -1.817355884 | 0.069162638 | 0.32696361 |
| 0.295572577 | 1.817323824 | 0.069167544 | 0.32696361 |
| 0.205331003 | -1.817034039 | 0.069211902 | 0.327135258 |
| 0.097570538 | -1.816827965 | 0.069243459 | 0.327246376 |
| 0.119909209 | -1.816723682 | 0.069259434 | 0.327246396 |
| 0.106333463 | 1.81672285 | 0.069259561 | 0.327246396 |
| 1.120440136 | 1.816573832 | 0.069282393 | 0.327316238 |
| 0.277461921 | 1.816430006 | 0.069304436 | 0.327339594 |
| 0.320697893 | 1.816394075 | 0.069309943 | 0.327339594 |
| 0.265584531 | -1.816383986 | 0.06931149 | 0.327339594 |
| 0.101679611 | -1.816289883 | 0.069325916 | 0.327369699 |
| 0.716710852 | -1.816191762 | 0.069340961 | 0.327402718 |
| 0.375407042 | -1.816060289 | 0.069361124 | 0.327433338 |
| 0.244268559 | -1.816044455 | 0.069363553 | 0.327433338 |
| 0.133363769 | -1.815916748 | 0.069383144 | 0.327487795 |
| 0.169325163 | 1.815771776 | 0.069405388 | 0.327554763 |
| 0.536273011 | -1.81564893 | 0.069424243 | 0.327605718 |
| 0.093896802 | -1.815334976 | 0.069472447 | 0.327795144 |
| 0.45877275 | 1.815236899 | 0.069487511 | 0.327828178 |
| 0.235702709 | 1.814996541 | 0.069524441 | 0.327964349 |
| 0.583418117 | 1.814832882 | 0.069549596 | 0.328044948 |
| 0.174362574 | -1.814703776 | 0.069569444 | 0.328100507 |
| 0.234880581 | -1.814533262 | 0.069595667 | 0.32817378 |
| 0.391062577 | -1.81449778 | 0.069601124 | 0.32817378 |
| 1.320332773 | 1.81430436 | 0.069630881 | 0.328247677 |
| 0.159876396 | 1.814290954 | 0.069632943 | 0.328247677 |
| 0.132013999 | 1.814135921 | 0.069656803 | 0.328322082 |
| 2.320863516 | -1.814078175 | 0.069665691 | 0.328325915 |
| 0.132803662 | 1.813864253 | 0.069698627 | 0.328426877 |
| 0.408381277 | 1.8137971 | 0.069708969 | 0.328426877 |
| 1.503073143 | 1.813732971 | 0.069718846 | 0.328426877 |
| 0.516853775 | 1.813707315 | 0.069722798 | 0.328426877 |
| 0.090588436 | 1.813670243 | 0.069728509 | 0.328426877 |
| 0.343688747 | 1.813624341 | 0.06973558 | 0.328426877 |
| 0.235767279 | -1.813413051 | 0.069768138 | 0.328542154 |
| 0.454109754 | 1.813201478 | 0.069800752 | 0.328628206 |
| 0.478720344 | 1.813189639 | 0.069802577 | 0.328628206 |
| 0.124550048 | 1.812743007 | 0.069871468 | 0.328864427 |
| 0.392206144 | 1.812726288 | 0.069874048 | 0.328864427 |

| | | | |
| --- | --- | --- | --- |
| 0.556877209 | 1.812673188 | 0.069882242 | 0.328864427 |
| 0.164117911 | -1.812654631 | 0.069885106 | 0.328864427 |
| 0.138512103 | -1.812563961 | 0.069899101 | 0.328892215 |
| 0.208434042 | -1.812453968 | 0.06991608 | 0.328934043 |
| 0.303119276 | -1.81218015 | 0.069958365 | 0.329094899 |
| 0.908574711 | 1.811598709 | 0.070048225 | 0.32947949 |
| 0.157767963 | 1.81115048 | 0.070117561 | 0.329767473 |
| 0.243143902 | -1.811084028 | 0.070127846 | 0.329777694 |
| 0.561051408 | -1.811016388 | 0.070138315 | 0.329778039 |
| 0.338348691 | 1.810978751 | 0.070144141 | 0.329778039 |
| 0.390066242 | -1.810674501 | 0.070191252 | 0.329961375 |
| 0.30571501 | 1.810534563 | 0.070212929 | 0.330002647 |
| 0.328988923 | -1.810323897 | 0.070245573 | 0.330002647 |
| 0.328988923 | -1.810323897 | 0.070245573 | 0.330002647 |
| 0.328988923 | -1.810323897 | 0.070245573 | 0.330002647 |
| 0.096634753 | 1.810296964 | 0.070249748 | 0.330002647 |
| 0.217069044 | -1.810294148 | 0.070250184 | 0.330002647 |
| 0.08170508 | -1.810251157 | 0.070256848 | 0.330002647 |
| 0.23371985 | -1.810176038 | 0.070268492 | 0.330019217 |
| 0.07119105 | -1.81009472 | 0.0702811 | 0.330040304 |
| 0.884507128 | -1.809693292 | 0.070343363 | 0.330294545 |
| 0.188933517 | -1.809554329 | 0.070364928 | 0.330357649 |
| 0.297864261 | -1.809466036 | 0.070378632 | 0.330383838 |
| 2.453907084 | 1.809096513 | 0.070436011 | 0.330595041 |
| 0.099277981 | -1.809071573 | 0.070439885 | 0.330595041 |
| 0.12925429 | 1.808480122 | 0.070531808 | 0.330982182 |
| 0.693807582 | 1.808397482 | 0.07054466 | 0.330982182 |
| 0.129451792 | 1.808383752 | 0.070546795 | 0.330982182 |
| 0.385570841 | 1.808312392 | 0.070557894 | 0.330996061 |
| 0.586535218 | 1.807573288 | 0.070672939 | 0.331497501 |
| 0.222614606 | -1.80737662 | 0.070703577 | 0.331535841 |
| 0.484939653 | -1.807329249 | 0.070710958 | 0.331535841 |
| 0.561095189 | -1.807268787 | 0.07072038 | 0.331535841 |
| 0.252297247 | -1.807236914 | 0.070725348 | 0.331535841 |
| 0.107185309 | 1.80722149 | 0.070727752 | 0.331535841 |
| 0.199703539 | -1.80720682 | 0.070730038 | 0.331535841 |
| 0.241646554 | -1.807015282 | 0.070759896 | 0.331604715 |
| 0.246828268 | -1.807007925 | 0.070761044 | 0.331604715 |
| 1.517655172 | 1.806914902 | 0.070775549 | 0.331634465 |
| 0.260122606 | -1.806776577 | 0.070797122 | 0.331697326 |
| 0.642998448 | 1.806435175 | 0.070850391 | 0.331908655 |
| 0.130958769 | -1.80637991 | 0.070859017 | 0.331910822 |
| 0.44015424 | -1.806031092 | 0.070913483 | 0.332127681 |
| 0.335543072 | 1.80569361 | 0.070966211 | 0.332336353 |
| 0.260185698 | 1.805608172 | 0.070979565 | 0.332360608 |

| | | | |
|---|---|---|---|
| 0.229575658 | 1.805506182 | 0.070995509 | 0.332396984 |
| 0.109915246 | 1.805443052 | 0.071005379 | 0.332404918 |
| 0.253327743 | -1.805359674 | 0.071018417 | 0.332427677 |
| 0.226798908 | -1.805138274 | 0.071053047 | 0.332533528 |
| 0.060805522 | -1.805110526 | 0.071057388 | 0.332533528 |
| 0.342379234 | 1.804930735 | 0.071085522 | 0.3326269 |
| 0.513685825 | 1.804780107 | 0.071109098 | 0.332698933 |
| 0.537222091 | -1.804709684 | 0.071120124 | 0.332712229 |
| 0.115755761 | 1.804618574 | 0.071134389 | 0.332740682 |
| 0.971985302 | 1.804531322 | 0.071148053 | 0.332766313 |
| 0.24113548 | 1.804354451 | 0.071175759 | 0.332857603 |
| 0.786484325 | -1.804275931 | 0.071188061 | 0.332876847 |
| 0.114976797 | -1.804170884 | 0.071204522 | 0.332915532 |
| 1.436237991 | -1.8038311 | 0.071257789 | 0.333126271 |
| 0.389841807 | 1.80373693 | 0.071272557 | 0.333135208 |
| 1.030948048 | 1.803714421 | 0.071276088 | 0.333135208 |
| 0.147029142 | -1.803510634 | 0.071308057 | 0.333246319 |
| 0.142244317 | 1.803314485 | 0.071338839 | 0.333351858 |
| 0.232392647 | -1.803179588 | 0.071360015 | 0.33341249 |
| 0.277985985 | -1.803071543 | 0.07137698 | 0.333453434 |
| 0.120202997 | -1.802882993 | 0.071406593 | 0.333530694 |
| 1.75989225 | 1.802815975 | 0.07141712 | 0.333530694 |
| 0.114931969 | 1.802733809 | 0.07143003 | 0.333530694 |
| 0.646208936 | -1.802720603 | 0.071432105 | 0.333530694 |
| 0.563743395 | -1.802625401 | 0.071447065 | 0.333530694 |
| 0.114076997 | 1.802608721 | 0.071449686 | 0.333530694 |
| 0.575011675 | -1.802569201 | 0.071455898 | 0.333530694 |
| 0.625314931 | -1.802501927 | 0.071466472 | 0.333530694 |
| 0.140485451 | -1.802496358 | 0.071467347 | 0.333530694 |
| 1.122291404 | -1.802429127 | 0.071477916 | 0.333540802 |
| 0.130903221 | 1.802378215 | 0.07148592 | 0.333540802 |
| 0.168020177 | -1.801925249 | 0.071557167 | 0.333796616 |
| 0.168020177 | -1.801925249 | 0.071557167 | 0.333796616 |
| 0.120385978 | 1.801698104 | 0.071592917 | 0.333925066 |
| 0.064542698 | 1.801603967 | 0.071607737 | 0.33395588 |
| 0.172207035 | -1.801382225 | 0.071642656 | 0.334080411 |
| 0.777824602 | 1.801299776 | 0.071655643 | 0.334102654 |
| 0.250213301 | 1.801247477 | 0.071663882 | 0.334102755 |
| 1.008582495 | 1.800836634 | 0.071728633 | 0.334366287 |
| 0.264016894 | 1.800669157 | 0.071755042 | 0.334406859 |
| 0.188822547 | 1.800666637 | 0.071755439 | 0.334406859 |
| 0.069226942 | 1.800581528 | 0.071768863 | 0.334406859 |
| 0.214065404 | -1.800572823 | 0.071770236 | 0.334406859 |
| 0.512846687 | 1.800117215 | 0.071842132 | 0.334703495 |
| 0.236711955 | -1.80000409 | 0.071859992 | 0.334709166 |

| | | | |
|---|---|---|---|
| 0.248809905 | 1.799989355 | 0.071862319 | 0.334709166 |
| 0.134619027 | -1.799953087 | 0.071868046 | 0.334709166 |
| 0.243815865 | -1.799720573 | 0.071904771 | 0.334841848 |
| 0.372648752 | -1.799304474 | 0.071970531 | 0.335109693 |
| 0.239417843 | -1.799206521 | 0.071986018 | 0.335143425 |
| 0.360991034 | -1.799131646 | 0.071997859 | 0.335160172 |
| 0.192569985 | 1.798931566 | 0.072029507 | 0.335218171 |
| 0.102148198 | 1.798908767 | 0.072033114 | 0.335218171 |
| 0.515513979 | -1.798896512 | 0.072035052 | 0.335218171 |
| 1.843675222 | 1.798570865 | 0.07208659 | 0.335419611 |
| 0.093298673 | 1.798492012 | 0.072099073 | 0.335439309 |
| 0.150831352 | 1.798111252 | 0.07215938 | 0.335681471 |
| 0.37052096 | -1.797804919 | 0.072207928 | 0.33585864 |
| 0.093820748 | -1.797766704 | 0.072213986 | 0.33585864 |
| 1.034436353 | -1.797659243 | 0.072231024 | 0.335899459 |
| 0.325954699 | -1.797311272 | 0.072286218 | 0.336117685 |
| 0.292349705 | -1.797247397 | 0.072296353 | 0.336126372 |
| 1.017713956 | -1.797082914 | 0.072322458 | 0.336200037 |
| 0.244959774 | -1.797043367 | 0.072328735 | 0.336200037 |
| 0.098968797 | 1.796952647 | 0.072343138 | 0.336228543 |
| 0.146931672 | 1.796562728 | 0.072405066 | 0.336477903 |
| 0.129922416 | 1.796409103 | 0.072429477 | 0.336552878 |
| 1.520528038 | 1.796281489 | 0.07244976 | 0.336605707 |
| 0.500141961 | -1.796233403 | 0.072457404 | 0.336605707 |
| 0.149132247 | 1.7961033 | 0.07247809 | 0.336663335 |
| 0.455512053 | -1.795781642 | 0.072529252 | 0.336862498 |
| 0.184550108 | -1.795704283 | 0.07254156 | 0.336881184 |
| 0.158332976 | -1.795252025 | 0.072613555 | 0.337161396 |
| 0.159789661 | -1.795221071 | 0.072618485 | 0.337161396 |
| 0.10145356 | -1.795118018 | 0.072634899 | 0.337199099 |
| 0.083001875 | -1.795026824 | 0.072649426 | 0.337228037 |
| 0.424895834 | -1.794940435 | 0.072663191 | 0.337253426 |
| 0.075250541 | -1.794816989 | 0.072682863 | 0.337306226 |
| 0.55288919 | 1.794752784 | 0.072693097 | 0.337315216 |
| 0.799582302 | -1.794656532 | 0.07270844 | 0.337344869 |
| 0.339270374 | -1.794608604 | 0.072716081 | 0.337344869 |
| 0.148232183 | 1.794469037 | 0.072738336 | 0.337409615 |
| 0.307523869 | -1.794239602 | 0.072774934 | 0.337540869 |
| 0.519774781 | 1.794157195 | 0.072788082 | 0.337563345 |
| 0.413555725 | -1.794074992 | 0.0728012 | 0.337585674 |
| 0.171529757 | -1.793587267 | 0.07287907 | 0.337908227 |
| 0.678618502 | -1.793409531 | 0.072907465 | 0.337982868 |
| 0.235523435 | -1.793336013 | 0.072919212 | 0.337982868 |
| 0.201207296 | 1.793330412 | 0.072920107 | 0.337982868 |
| 0.996253141 | 1.793038984 | 0.072966691 | 0.338160232 |

| | | | |
|---|---|---|---|
| 0.410367973 | -1.792950313 | 0.072980869 | 0.338187393 |
| 0.418575683 | -1.792650461 | 0.073028832 | 0.338336781 |
| 1.089078459 | 1.792644724 | 0.07302975 | 0.338336781 |
| 0.714986315 | -1.79257755 | 0.073040499 | 0.338348023 |
| 0.1964286 | 1.792366203 | 0.073074325 | 0.338466154 |
| 0.558777703 | 1.792249197 | 0.073093057 | 0.338480669 |
| 0.1566005 | -1.792195922 | 0.073101588 | 0.338480669 |
| 0.134625902 | 1.792190638 | 0.073102434 | 0.338480669 |
| 1.031333165 | -1.792105401 | 0.073116084 | 0.338505322 |
| 0.146971342 | 1.791986984 | 0.073135051 | 0.338554583 |
| 0.485089684 | 1.791465269 | 0.073218663 | 0.338903052 |
| 1.913142627 | 1.79113948 | 0.073270915 | 0.339106302 |
| 0.423918663 | -1.791000545 | 0.073293207 | 0.339170866 |
| 0.133184307 | -1.79057999 | 0.07336072 | 0.33941602 |
| 0.191089086 | 1.790538175 | 0.073367436 | 0.33941602 |
| 0.214059952 | -1.790514563 | 0.073371228 | 0.33941602 |
| 0.165531704 | 1.790447854 | 0.073381943 | 0.339426968 |
| 0.868253689 | -1.790250278 | 0.073413686 | 0.33950112 |
| 0.536734118 | 1.790244122 | 0.073414675 | 0.33950112 |
| 0.331605083 | 1.790180282 | 0.073424934 | 0.339509947 |
| 0.135555435 | -1.790128135 | 0.073433315 | 0.339510088 |
| 0.491151164 | -1.790037781 | 0.073447838 | 0.339538624 |
| 1.970668681 | 1.789945661 | 0.073462647 | 0.339568476 |
| 0.095569376 | 1.789548363 | 0.073526546 | 0.339825203 |
| 0.135073862 | 1.789290607 | 0.073568026 | 0.339978268 |
| 0.431623573 | -1.78892008 | 0.073627687 | 0.340211287 |
| 1.533641449 | 1.788873538 | 0.073635184 | 0.340211287 |
| 0.59392807 | -1.788704977 | 0.073662341 | 0.340298087 |
| 0.147780872 | 1.788121162 | 0.073756462 | 0.340694187 |
| 0.668628597 | 1.788029878 | 0.073771188 | 0.340723497 |
| 0.101199423 | -1.7876942 | 0.073825358 | 0.340934962 |
| 0.080918514 | -1.78760489 | 0.073839776 | 0.340962818 |
| 0.152906337 | 1.787376131 | 0.073876717 | 0.341094657 |
| 0.165315479 | -1.787149779 | 0.073913284 | 0.341189054 |
| 0.43883306 | -1.787145685 | 0.073913945 | 0.341189054 |
| 0.289694742 | -1.787077135 | 0.073925022 | 0.341201449 |
| 0.306268283 | -1.786889436 | 0.07395536 | 0.341291731 |
| 0.257696613 | 1.786852252 | 0.073961372 | 0.341291731 |
| 0.119120307 | -1.78673708 | 0.073979993 | 0.341314196 |
| 0.1509181 | 1.786718303 | 0.073983029 | 0.341314196 |
| 0.209133953 | 1.786660809 | 0.073992327 | 0.341318361 |
| 0.077465912 | 1.786199022 | 0.074067039 | 0.341624241 |
| 0.785339968 | -1.78592156 | 0.07411196 | 0.341792656 |
| 1.007694573 | 1.785698924 | 0.07414802 | 0.341920175 |
| 0.774526555 | -1.785636584 | 0.074158119 | 0.341927968 |

| | | | |
|---|---|---|---|
| 1.876636612 | -1.785233603 | 0.074223433 | 0.342190312 |
| 0.092150562 | 1.785072524 | 0.074249554 | 0.342255455 |
| 1.853263254 | -1.785013846 | 0.074259071 | 0.342255455 |
| 0.325509513 | -1.78499075 | 0.074262817 | 0.342255455 |
| 0.193886584 | -1.784691198 | 0.074311419 | 0.342440631 |
| 0.112787992 | 1.784291459 | 0.074376317 | 0.342700852 |
| 0.714591844 | -1.784188082 | 0.074393108 | 0.34272119 |
| 0.457984852 | 1.784084186 | 0.074409987 | 0.34272119 |
| 0.251575733 | -1.784071125 | 0.074412109 | 0.34272119 |
| 0.134412155 | -1.784056721 | 0.074414449 | 0.34272119 |
| 0.416359867 | -1.783902638 | 0.074439487 | 0.342797675 |
| 1.491823232 | -1.783694806 | 0.074473271 | 0.34291441 |
| 0.198224904 | 1.783583786 | 0.074491322 | 0.342958689 |
| 1.025656031 | -1.783530227 | 0.074500032 | 0.342959953 |
| 0.287248147 | 1.783264236 | 0.0745433 | 0.343120288 |
| 0.128301105 | -1.783088795 | 0.07457185 | 0.34317276 |
| 0.512757365 | -1.782966205 | 0.074591805 | 0.34317276 |
| 0.136828768 | 1.782962623 | 0.074592388 | 0.34317276 |
| 0.087238759 | -1.782943371 | 0.074595522 | 0.34317276 |
| 0.483277452 | -1.782934893 | 0.074596902 | 0.34317276 |
| 0.14693221 | 1.782749099 | 0.074627155 | 0.343244721 |
| 0.796388122 | -1.782735134 | 0.074629429 | 0.343244721 |
| 0.403255212 | -1.782586673 | 0.074653611 | 0.343317103 |
| 0.174017251 | -1.782416906 | 0.074681271 | 0.343405462 |
| 0.400199945 | 1.78232654 | 0.074695997 | 0.343434338 |
| 0.104510086 | 1.782089197 | 0.074734687 | 0.343573374 |
| 0.168461883 | -1.781948134 | 0.07475769 | 0.343640268 |
| 0.173724799 | -1.781525259 | 0.074826682 | 0.343918522 |
| 0.109686893 | 1.781351674 | 0.074855018 | 0.344009869 |
| 0.404994622 | -1.781058849 | 0.074902837 | 0.344160896 |
| 0.274694507 | -1.780947722 | 0.074920991 | 0.344160896 |
| 1.801925038 | 1.780879648 | 0.074932114 | 0.344160896 |
| 0.146647725 | -1.780852688 | 0.074936519 | 0.344160896 |
| 0.206487286 | 1.780844443 | 0.074937867 | 0.344160896 |
| 0.233738722 | -1.780839532 | 0.074938669 | 0.344160896 |
| 0.223624758 | -1.780642342 | 0.074970898 | 0.344262185 |
| 0.288203926 | -1.780600985 | 0.074977659 | 0.344262185 |
| 1.776077135 | -1.7804977 | 0.074994545 | 0.344300839 |
| 0.29229145 | -1.780424237 | 0.075006558 | 0.34431711 |
| 0.362384399 | -1.780235292 | 0.075037462 | 0.344420086 |
| 0.270401924 | -1.780010324 | 0.075074271 | 0.344550143 |
| 0.142337228 | -1.779877433 | 0.075096022 | 0.344562502 |
| 0.765975008 | 1.779800881 | 0.075108553 | 0.344562502 |
| 0.130097453 | -1.779759848 | 0.075115271 | 0.344562502 |
| 2.366261906 | -1.779738714 | 0.075118732 | 0.344562502 |

| | | | |
|---|---|---|---|
| 0.531741888 | 1.779734467 | 0.075119427 | 0.344562502 |
| 0.639242134 | -1.779683258 | 0.075127812 | 0.344562502 |
| 0.082152855 | 1.779236683 | 0.075200967 | 0.344859114 |
| 0.209701099 | 1.779133977 | 0.075217799 | 0.344897405 |
| 0.464260512 | 1.779052365 | 0.075231177 | 0.344919847 |
| 0.297024269 | -1.778543405 | 0.07531465 | 0.345263618 |
| 0.108997365 | 1.778363366 | 0.075344195 | 0.345322891 |
| 0.193062994 | 1.778361107 | 0.075344566 | 0.345322891 |
| 0.682998217 | -1.778276909 | 0.075358387 | 0.345347305 |
| 0.187616904 | 1.778142336 | 0.075380481 | 0.345409623 |
| 0.273791302 | -1.778046389 | 0.075396236 | 0.345442887 |
| 0.108693156 | 1.777936144 | 0.075414343 | 0.345486914 |
| 0.226285259 | 1.777808959 | 0.075435237 | 0.345514621 |
| 0.284045018 | 1.777766838 | 0.075442157 | 0.345514621 |
| 1.733739846 | -1.777744147 | 0.075445885 | 0.345514621 |
| 0.196839752 | -1.777586598 | 0.075471777 | 0.345563288 |
| 0.325624119 | -1.777576047 | 0.075473511 | 0.345563288 |
| 0.30618582 | -1.777198867 | 0.075535526 | 0.345808288 |
| 0.372976269 | -1.777044372 | 0.07556094 | 0.345845895 |
| 0.308096533 | 1.777039137 | 0.075561801 | 0.345845895 |
| 0.162210148 | -1.776970137 | 0.075573153 | 0.345845895 |
| 0.296698059 | -1.776942109 | 0.075577765 | 0.345845895 |
| 0.166848013 | -1.776787649 | 0.075603185 | 0.345923282 |
| 0.128588511 | -1.776497001 | 0.075651036 | 0.346040369 |
| 1.359678924 | -1.776484337 | 0.075653121 | 0.346040369 |
| 0.645853122 | 1.776477134 | 0.075654308 | 0.346040369 |
| 0.3415598 | 1.776359437 | 0.075673692 | 0.346090099 |
| 1.431302086 | 1.776081072 | 0.075719556 | 0.346260903 |
| 0.173905109 | -1.775976089 | 0.075736858 | 0.346301078 |
| 0.141975039 | -1.775801854 | 0.075765582 | 0.346382071 |
| 0.165445838 | 1.775757524 | 0.075772892 | 0.346382071 |
| 0.165393989 | -1.775637483 | 0.075792688 | 0.346382071 |
| 0.147361297 | 1.775629309 | 0.075794036 | 0.346382071 |
| 0.313213711 | -1.775610315 | 0.075797169 | 0.346382071 |
| 0.111377742 | -1.775305716 | 0.075847422 | 0.346572768 |
| 0.612190121 | -1.775105337 | 0.075880496 | 0.346673881 |
| 0.240301069 | 1.775035922 | 0.075891956 | 0.346673881 |
| 0.103169679 | -1.775000953 | 0.07589773 | 0.346673881 |
| 0.095361566 | 1.774933744 | 0.075908828 | 0.346673881 |
| 0.141571087 | -1.774913422 | 0.075912184 | 0.346673881 |
| 0.349027968 | 1.774759312 | 0.075937637 | 0.346751175 |
| 0.06450118 | 1.774569971 | 0.075968919 | 0.346846638 |
| 0.373318348 | 1.77452951 | 0.075975605 | 0.346846638 |
| 0.276898271 | -1.774044306 | 0.076055822 | 0.347149358 |
| 0.306282994 | 1.774025142 | 0.076058992 | 0.347149358 |

| | | | |
|---|---|---|---|
| 0.136439667 | 1.773678708 | 0.07611631 | 0.347333716 |
| 0.243272285 | -1.773665762 | 0.076118453 | 0.347333716 |
| 0.425645547 | -1.773626133 | 0.076125012 | 0.347333716 |
| 0.543513291 | 1.773372424 | 0.076167015 | 0.347460289 |
| 0.12008542 | -1.773355336 | 0.076169845 | 0.347460289 |
| 0.303481555 | -1.772988521 | 0.076230609 | 0.347698463 |
| 0.730555091 | 1.772746098 | 0.076270789 | 0.347830196 |
| 0.371166055 | -1.772702554 | 0.076278008 | 0.347830196 |
| 1.45467955 | -1.772659442 | 0.076285156 | 0.347830196 |
| 1.836750592 | 1.772530399 | 0.076306554 | 0.347888749 |
| 0.168545648 | 1.772427821 | 0.076323567 | 0.3479273 |
| 0.237467133 | -1.772336942 | 0.076338642 | 0.347957009 |
| 0.143484895 | -1.772248523 | 0.076353312 | 0.347984863 |
| 1.27699474 | 1.772089353 | 0.076379726 | 0.34806623 |
| 0.272187959 | -1.771733137 | 0.076438866 | 0.348296696 |
| 0.086760755 | 1.77160296 | 0.076460488 | 0.348332031 |
| 1.921086336 | -1.77158329 | 0.076463756 | 0.348332031 |
| 0.29643938 | -1.771273379 | 0.076515252 | 0.348493525 |
| 0.382445998 | -1.771266782 | 0.076516349 | 0.348493525 |
| 0.811160624 | -1.771019442 | 0.076557469 | 0.348641753 |
| 0.258058901 | -1.770367824 | 0.076665886 | 0.349046453 |
| 1.419310887 | -1.770361152 | 0.076666997 | 0.349046453 |
| 1.124106278 | 1.770330555 | 0.076672091 | 0.349046453 |
| 0.661185135 | -1.770272375 | 0.076681778 | 0.349051468 |
| 0.231083617 | -1.770152135 | 0.0767018 | 0.349103527 |
| 1.042999352 | 1.769634091 | 0.076788116 | 0.349457267 |
| 0.194779012 | -1.769457797 | 0.076817508 | 0.3495519 |
| 0.383894954 | 1.769295739 | 0.076844534 | 0.349604768 |
| 0.10154588 | 1.769285013 | 0.076846323 | 0.349604768 |
| 0.732643041 | 1.76899677 | 0.076894414 | 0.349784411 |
| 0.471448664 | -1.768885111 | 0.076913049 | 0.349830044 |
| 0.140192062 | -1.768657838 | 0.076950992 | 0.349963473 |
| 0.384685276 | 1.768511381 | 0.076975451 | 0.350035555 |
| 0.312156199 | -1.768069611 | 0.077049267 | 0.350332039 |
| 0.205440762 | -1.767959201 | 0.077067725 | 0.35037678 |
| 0.471645085 | 1.767830037 | 0.077089322 | 0.350408829 |
| 0.213684871 | -1.767813957 | 0.077092011 | 0.350408829 |
| 0.383107226 | -1.767478288 | 0.077148162 | 0.350621378 |
| 0.152139467 | 1.767393307 | 0.077162383 | 0.350621378 |
| 0.150383876 | -1.767293489 | 0.07717909 | 0.350621378 |
| 0.88701833 | -1.767256933 | 0.077185209 | 0.350621378 |
| 0.308886755 | -1.76722889 | 0.077189903 | 0.350621378 |
| 0.226350331 | 1.767225237 | 0.077190515 | 0.350621378 |
| 0.085330139 | -1.76695331 | 0.077236048 | 0.350769907 |
| 0.067671626 | 1.766926915 | 0.077240469 | 0.350769907 |

| | | | |
|---|---|---|---|
| 0.307469305 | 1.766795328 | 0.077262511 | 0.3508088 |
| 0.34409325 | -1.766772776 | 0.07726629 | 0.3508088 |
| 0.134005326 | 1.766685212 | 0.077280961 | 0.350836236 |
| 0.482195764 | 1.766473197 | 0.077316494 | 0.35095836 |
| 0.927145162 | -1.76623718 | 0.077356066 | 0.351098786 |
| 0.155355855 | 1.765638044 | 0.077456593 | 0.351515812 |
| 0.447603098 | -1.765500403 | 0.077479703 | 0.351581445 |
| 1.088430076 | -1.765414694 | 0.077494096 | 0.351607515 |
| 0.326649734 | 1.765102885 | 0.077546476 | 0.351775918 |
| 0.94215011 | -1.765090745 | 0.077548516 | 0.351775918 |
| 0.055721598 | 1.764976733 | 0.077567676 | 0.351804573 |
| 0.090805931 | 1.764950185 | 0.077572138 | 0.351804573 |
| 0.342473349 | -1.76472492 | 0.077610008 | 0.351911438 |
| 0.253997418 | 1.764707053 | 0.077613013 | 0.351911438 |
| 0.380323302 | -1.764511745 | 0.07764586 | 0.351981582 |
| 0.426733595 | -1.764474314 | 0.077652156 | 0.351981582 |
| 1.019650169 | 1.764460654 | 0.077654454 | 0.351981582 |
| 0.081622271 | 1.764345223 | 0.077673875 | 0.352014255 |
| 0.273947969 | -1.764314891 | 0.077678978 | 0.352014255 |
| 0.291784508 | -1.764085646 | 0.077717561 | 0.352092424 |
| 0.545223717 | -1.76407884 | 0.077718707 | 0.352092424 |
| 0.340414991 | 1.764008217 | 0.077730596 | 0.352092424 |
| 0.163210533 | -1.764006605 | 0.077730867 | 0.352092424 |
| 0.129724968 | 1.763953956 | 0.077739731 | 0.35209335 |
| 0.328788259 | -1.763808583 | 0.077764212 | 0.352164996 |
| 0.360761415 | 1.763652473 | 0.077790507 | 0.352225117 |
| 0.136008097 | -1.763626909 | 0.077794814 | 0.352225117 |
| 0.089076492 | -1.763462501 | 0.077822516 | 0.352305671 |
| 0.161314611 | 1.763397883 | 0.077833407 | 0.352305671 |
| 0.147634604 | -1.763367063 | 0.077838601 | 0.352305671 |
| 0.604943062 | -1.76328261 | 0.077852837 | 0.352330881 |
| 0.913783913 | 1.76315638 | 0.077874118 | 0.35238797 |
| 0.155187527 | 1.763044129 | 0.077893047 | 0.352434399 |
| 0.172624066 | -1.762817842 | 0.077931217 | 0.352567868 |
| 0.128096627 | 1.762719662 | 0.077947783 | 0.352603577 |
| 0.689380163 | -1.76255629 | 0.077975355 | 0.352689061 |
| 0.289552778 | -1.762438441 | 0.077995249 | 0.352704364 |
| 0.192226316 | 1.76243347 | 0.077996088 | 0.352704364 |
| 1.073554824 | -1.762331843 | 0.078013247 | 0.352742726 |
| 0.146598428 | -1.762179357 | 0.078038999 | 0.352819928 |
| 0.160623547 | 1.762031547 | 0.078063968 | 0.352893573 |
| 0.102147249 | -1.761792317 | 0.078104393 | 0.353037067 |
| 0.181252793 | 1.76171836 | 0.078116894 | 0.353054323 |
| 0.15850979 | 1.761613126 | 0.078134685 | 0.353058767 |
| 0.10172227 | -1.761589281 | 0.078138716 | 0.353058767 |

| | | | |
|---|---|---|---|
| 0.239324915 | 1.761540231 | 0.07814701 | 0.353058767 |
| 0.13890698 | 1.761414729 | 0.078168234 | 0.353058767 |
| 0.600338069 | -1.761400372 | 0.078170662 | 0.353058767 |
| 0.730677035 | -1.761364461 | 0.078176736 | 0.353058767 |
| 1.454994693 | -1.76135307 | 0.078178663 | 0.353058767 |
| 0.477998135 | 1.761111284 | 0.078219569 | 0.353204271 |
| 0.086359462 | 1.760972571 | 0.078243046 | 0.353206358 |
| 0.114021413 | 1.760951579 | 0.078246599 | 0.353206358 |
| 0.161271291 | 1.76092522 | 0.078251061 | 0.353206358 |
| 0.136336136 | -1.760903244 | 0.078254781 | 0.353206358 |
| 1.828694426 | 1.760641236 | 0.078299145 | 0.353367368 |
| 0.084396775 | -1.760537389 | 0.078316734 | 0.353370005 |
| 0.309003205 | 1.760535161 | 0.078317111 | 0.353370005 |
| 0.211168681 | -1.760346201 | 0.078349125 | 0.353475225 |
| 0.616371964 | 1.760232513 | 0.078368391 | 0.353522918 |
| 1.035806551 | -1.759946419 | 0.078416892 | 0.353682361 |
| 0.299976721 | 1.7599214 | 0.078421134 | 0.353682361 |
| 0.089677808 | 1.759304873 | 0.078525739 | 0.354114852 |
| 0.258171091 | -1.759249921 | 0.078535068 | 0.354117646 |
| 1.351716313 | 1.759193786 | 0.078544599 | 0.354121349 |
| 1.029741889 | -1.759136145 | 0.078554387 | 0.354126207 |
| 0.686640505 | 1.758800318 | 0.078611431 | 0.354344074 |
| 0.157469881 | -1.75865738 | 0.078635721 | 0.35441427 |
| 0.349284275 | 1.758376472 | 0.078683474 | 0.354518585 |
| 0.399169999 | -1.758372046 | 0.078684226 | 0.354518585 |
| 0.145539564 | -1.758367354 | 0.078685024 | 0.354518585 |
| 0.153818447 | 1.758141484 | 0.078723439 | 0.354652363 |
| 0.119580689 | 1.757818135 | 0.078778459 | 0.354805773 |
| 0.221043471 | -1.757807277 | 0.078780307 | 0.354805773 |
| 0.398170437 | 1.757787508 | 0.078783672 | 0.354805773 |
| 1.100535696 | -1.75763108 | 0.078810302 | 0.354886393 |
| 0.590557124 | 1.757545362 | 0.078824897 | 0.354912809 |
| 0.316143594 | -1.757490293 | 0.078834275 | 0.354915729 |
| 2.325841964 | 1.757430172 | 0.078844514 | 0.354922527 |
| 0.217659412 | 1.757347185 | 0.07885865 | 0.354934137 |
| 1.013116068 | -1.757312532 | 0.078864553 | 0.354934137 |
| 0.247759772 | -1.757243862 | 0.078876252 | 0.354947499 |
| 0.242406067 | -1.756988955 | 0.078919692 | 0.355103678 |
| 0.431450363 | 1.756740915 | 0.07896198 | 0.355254641 |
| 0.113231107 | -1.755809561 | 0.079120931 | 0.355895086 |
| 0.087398385 | -1.755804254 | 0.079121838 | 0.355895086 |
| 0.293098576 | -1.755724799 | 0.07913541 | 0.35591676 |
| 0.420470775 | -1.755567725 | 0.079162247 | 0.355998081 |
| 0.246827742 | 1.755486172 | 0.079176184 | 0.356012457 |
| 1.804769951 | -1.7554269 | 0.079186314 | 0.356012457 |

| | | | |
| --- | --- | --- | --- |
| 0.660964701 | -1.755395315 | 0.079191713 | 0.356012457 |
| 0.214519241 | -1.755104743 | 0.079241393 | 0.356196414 |
| 0.159569384 | 1.755044181 | 0.079251751 | 0.356203591 |
| 0.088267784 | -1.754964446 | 0.079265389 | 0.356225511 |
| 0.12071367 | -1.754856692 | 0.079283824 | 0.356268976 |
| 1.849760961 | -1.7546578 | 0.079317858 | 0.356382527 |
| 0.586916018 | -1.754569063 | 0.079333047 | 0.356411384 |
| 0.459217816 | -1.754514691 | 0.079342355 | 0.356413818 |
| 0.090884965 | 1.754276754 | 0.079383097 | 0.356534809 |
| 0.510683989 | 1.754238123 | 0.079389713 | 0.356534809 |
| 0.110733923 | 1.754198903 | 0.079396431 | 0.356534809 |
| 0.072137138 | 1.754152583 | 0.079404366 | 0.356534809 |
| 0.580666161 | -1.753464497 | 0.079522308 | 0.357024958 |
| 0.20474948 | -1.753411973 | 0.079531317 | 0.35702598 |
| 0.561498539 | 1.753344196 | 0.079542944 | 0.35703875 |
| 0.346120511 | -1.753153957 | 0.079575584 | 0.357145832 |
| 0.187448666 | -1.7529234 | 0.079615156 | 0.357277901 |
| 0.457535758 | -1.75288013 | 0.079622585 | 0.357277901 |
| 0.326018178 | -1.752713822 | 0.079651142 | 0.3573666 |
| 0.120852468 | 1.752538828 | 0.079681199 | 0.357462011 |
| 0.242886074 | -1.752397299 | 0.079705516 | 0.357531647 |
| 0.173100905 | 1.751905096 | 0.079790128 | 0.357871708 |
| 0.289528285 | -1.751332605 | 0.079888634 | 0.358272845 |
| 0.076684154 | -1.751260014 | 0.079901132 | 0.358272845 |
| 0.611285232 | -1.75123174 | 0.079906 | 0.358272845 |
| 0.557918168 | 1.751157114 | 0.07991885 | 0.358280801 |
| 0.315479364 | -1.751119089 | 0.079925399 | 0.358280801 |
| 0.210679497 | 1.751057467 | 0.079936012 | 0.358288873 |
| 0.735554722 | -1.750940354 | 0.079956185 | 0.358323113 |
| 0.097188206 | 1.750910795 | 0.079961277 | 0.358323113 |
| 0.59953455 | -1.750708514 | 0.079996132 | 0.3584398 |
| 0.138979001 | -1.750469098 | 0.080037402 | 0.358585199 |
| 0.301042837 | -1.750373498 | 0.080053886 | 0.358619534 |
| 0.343977994 | -1.750064663 | 0.080107156 | 0.358818637 |
| 0.250383975 | -1.749937539 | 0.080129092 | 0.358853192 |
| 1.067294495 | 1.74990256 | 0.080135129 | 0.358853192 |
| 0.369881848 | -1.749866518 | 0.080141349 | 0.358853192 |
| 0.354038055 | -1.749548467 | 0.080196259 | 0.359040179 |
| 0.40871094 | 1.749522344 | 0.08020077 | 0.359040179 |
| 0.786474806 | -1.749385366 | 0.080224429 | 0.359106554 |
| 0.27729951 | 1.749225181 | 0.080252103 | 0.359190886 |
| 1.842938074 | 1.749130725 | 0.080268425 | 0.359224396 |
| 0.287518206 | -1.749070591 | 0.080278818 | 0.359231365 |
| 0.187597442 | -1.748925549 | 0.08030389 | 0.35930401 |
| 0.183129368 | 1.748493538 | 0.080378604 | 0.359598731 |

| | | | |
|---|---|---|---|
| 1.057776909 | 1.748353718 | 0.080402797 | 0.35966739 |
| 0.164859543 | -1.748231303 | 0.080423983 | 0.359722587 |
| 0.167300718 | 1.748114645 | 0.080444178 | 0.359773333 |
| 0.857229189 | -1.747612849 | 0.080531089 | 0.360122416 |
| 0.415443587 | -1.747231096 | 0.08059726 | 0.360378685 |
| 0.112896183 | -1.747051797 | 0.080628354 | 0.360433264 |
| 0.156959005 | -1.747019129 | 0.08063402 | 0.360433264 |
| 0.269867237 | -1.747007363 | 0.080636061 | 0.360433264 |
| 0.359003855 | -1.746651106 | 0.080697877 | 0.36066992 |
| 0.085605066 | -1.746425571 | 0.08073703 | 0.36080525 |
| 0.110836142 | 1.746136569 | 0.080787224 | 0.360989883 |
| 0.374416656 | -1.745945045 | 0.080820502 | 0.361019551 |
| 0.374416656 | -1.745945045 | 0.080820502 | 0.361019551 |
| 0.374416656 | -1.745945045 | 0.080820502 | 0.361019551 |
| 0.282340322 | -1.745581575 | 0.080883686 | 0.361262102 |
| 1.001951257 | 1.745444982 | 0.080907442 | 0.361272299 |
| 0.718889877 | -1.74544249 | 0.080907875 | 0.361272299 |
| 0.939001517 | -1.745415175 | 0.080912626 | 0.361272299 |
| 0.366807051 | -1.745260035 | 0.080939615 | 0.361353121 |
| 0.110854008 | 1.745208514 | 0.08094858 | 0.361353465 |
| 0.227172542 | 1.745086507 | 0.080969812 | 0.361408564 |
| 0.118350335 | 1.74488568 | 0.08100477 | 0.361518986 |
| 0.383842266 | -1.744842238 | 0.081012334 | 0.361518986 |
| 0.087953607 | 1.744594252 | 0.081055522 | 0.361672016 |
| 0.172775147 | 1.744172765 | 0.081128969 | 0.361914899 |
| 0.369995817 | 1.744069581 | 0.081146958 | 0.361914899 |
| 0.129601612 | -1.744068499 | 0.081147146 | 0.361914899 |
| 0.294670466 | -1.744046386 | 0.081151002 | 0.361914899 |
| 0.187285931 | -1.744026538 | 0.081154462 | 0.361914899 |
| 0.123593069 | 1.743616254 | 0.081226027 | 0.362135112 |
| 1.589478089 | -1.743590261 | 0.081230563 | 0.362135112 |
| 1.589478089 | -1.743590261 | 0.081230563 | 0.362135112 |
| 0.47439651 | 1.743348408 | 0.081272774 | 0.362283572 |
| 0.147985677 | -1.743064334 | 0.081322378 | 0.362464946 |
| 0.186806239 | 1.742879061 | 0.081354742 | 0.362569452 |
| 0.117002956 | 1.742720814 | 0.081382394 | 0.362617877 |
| 0.392958668 | -1.742714798 | 0.081383445 | 0.362617877 |
| 0.428350334 | 1.742345828 | 0.081447949 | 0.362855565 |
| 0.193532916 | -1.742307569 | 0.08145464 | 0.362855565 |
| 0.241931054 | 1.742214362 | 0.081470942 | 0.362888426 |
| 0.166330384 | 1.741976937 | 0.08151248 | 0.363005313 |
| 0.307786003 | -1.741962306 | 0.08151504 | 0.363005313 |
| 0.344764648 | -1.741446671 | 0.081605313 | 0.363367521 |
| 0.100270082 | -1.74110908 | 0.08166446 | 0.363591066 |
| 1.361143584 | 1.740982173 | 0.081686703 | 0.36362746 |

| | | | |
|---|---|---|---|
| 0.429988009 | 1.740960392 | 0.081690522 | 0.36362746 |
| 0.088102724 | -1.740667346 | 0.081741905 | 0.363809765 |
| 1.439696581 | -1.740624768 | 0.081749373 | 0.363809765 |
| 0.23192714 | 1.740324786 | 0.081802004 | 0.364004147 |
| 0.200850671 | -1.739871621 | 0.081881563 | 0.364318295 |
| 0.95265255 | 1.739702796 | 0.081911218 | 0.364410363 |
| 0.175279665 | -1.739586404 | 0.081931668 | 0.364461463 |
| 0.182280488 | -1.739114566 | 0.082014613 | 0.364776226 |
| 0.11809055 | 1.739081824 | 0.082020371 | 0.364776226 |
| 0.530639222 | 1.738855935 | 0.082060107 | 0.364901945 |
| 0.330926126 | -1.738808915 | 0.08206838 | 0.364901945 |
| 0.195019736 | -1.738751627 | 0.082078461 | 0.364901945 |
| 0.215769087 | -1.738675398 | 0.082091876 | 0.364901945 |
| 0.596779574 | -1.73866609 | 0.082093514 | 0.364901945 |
| 0.507666987 | 1.73854039 | 0.08211564 | 0.364949008 |
| 0.148264804 | 1.738503953 | 0.082122054 | 0.364949008 |
| 0.195327574 | 1.738253417 | 0.082166171 | 0.365105155 |
| 0.07258348 | -1.738170012 | 0.082180861 | 0.365126273 |
| 0.390245129 | -1.738109587 | 0.082191506 | 0.365126273 |
| 0.414614478 | -1.738073495 | 0.082197864 | 0.365126273 |
| 1.191515179 | -1.737730902 | 0.082258241 | 0.365354551 |
| 0.690234721 | 1.737590071 | 0.082283071 | 0.365424914 |
| 0.318072904 | -1.737116526 | 0.082366605 | 0.365755944 |
| 1.081058959 | 1.73675805 | 0.082429886 | 0.365996978 |
| 0.652602732 | -1.736661847 | 0.082446876 | 0.366000275 |
| 0.612317531 | 1.736651898 | 0.082448633 | 0.366000275 |
| 0.643962195 | 1.736327698 | 0.082505908 | 0.36620749 |
| 0.974124415 | 1.736285724 | 0.082513326 | 0.36620749 |
| 0.135245735 | 1.736144888 | 0.082538219 | 0.366241546 |
| 0.884703412 | -1.736114541 | 0.082543584 | 0.366241546 |
| 0.944665703 | -1.736089429 | 0.082548023 | 0.366241546 |
| 0.156044005 | -1.735949301 | 0.082572799 | 0.366311498 |
| 0.176791602 | 1.735894419 | 0.082582505 | 0.366314585 |
| 0.30130412 | -1.735774763 | 0.082603668 | 0.36636622 |
| 0.158909602 | -1.735726715 | 0.082612168 | 0.36636622 |
| 0.255338915 | -1.735648431 | 0.082626017 | 0.366387675 |
| 0.135248131 | -1.735456971 | 0.082659897 | 0.366497936 |
| 0.880619402 | -1.735340882 | 0.082680445 | 0.36654907 |
| 0.221277895 | -1.735183818 | 0.082708252 | 0.36663237 |
| 0.132174527 | 1.735020435 | 0.082737186 | 0.366720648 |
| 0.261368527 | -1.734924535 | 0.082754173 | 0.366742761 |
| 0.298121988 | -1.734890426 | 0.082760215 | 0.366742761 |
| 0.288863998 | 1.7346176 | 0.08280856 | 0.366904596 |
| 0.224466343 | -1.734548492 | 0.08282081 | 0.366904596 |
| 0.170419048 | -1.734531577 | 0.082823808 | 0.366904596 |

| | | | |
| --- | --- | --- | --- |
| 1.421508931 | -1.73427579 | 0.082869161 | 0.367065513 |
| 0.183726816 | 1.733967228 | 0.082923898 | 0.367243367 |
| 0.360018953 | -1.733947615 | 0.082927378 | 0.367243367 |
| 0.349178313 | -1.733398544 | 0.083024856 | 0.367635003 |
| 0.145325139 | -1.733063603 | 0.083084365 | 0.367841028 |
| 0.200402463 | -1.733034832 | 0.083089478 | 0.367841028 |
| 0.334760913 | -1.732521509 | 0.083180751 | 0.368181218 |
| 0.764972049 | 1.732476363 | 0.083188782 | 0.368181218 |
| 0.389869231 | -1.732449909 | 0.083193488 | 0.368181218 |
| 0.165213197 | 1.7320421 | 0.083266067 | 0.368445497 |
| 0.250811493 | -1.732012548 | 0.083271328 | 0.368445497 |
| 0.558445512 | -1.73192687 | 0.083286584 | 0.368472897 |
| 0.078348418 | 1.731832739 | 0.083303347 | 0.368506962 |
| 0.583587818 | 1.731773389 | 0.083313918 | 0.368513629 |
| 0.075889162 | -1.731525947 | 0.083358001 | 0.368633633 |
| 1.440440096 | 1.731441546 | 0.083373042 | 0.368633633 |
| 0.277677455 | -1.731431528 | 0.083374827 | 0.368633633 |
| 0.082864532 | -1.731385943 | 0.083382952 | 0.368633633 |
| 1.056917879 | -1.731366699 | 0.083386382 | 0.368633633 |
| 0.3899728 | -1.731307698 | 0.083396899 | 0.368640044 |
| 0.266274007 | -1.731072022 | 0.08343892 | 0.368785694 |
| 1.451916909 | 1.730833147 | 0.083481528 | 0.36893391 |
| 0.313989144 | -1.730712152 | 0.083503117 | 0.36898921 |
| 0.503782744 | 1.730635888 | 0.083516727 | 0.369009245 |
| 0.171595104 | -1.730572677 | 0.083528008 | 0.36901899 |
| 0.277892277 | 1.730484329 | 0.083543779 | 0.369048561 |
| 0.793000469 | -1.730233754 | 0.08358852 | 0.369206089 |
| 0.377095324 | -1.730127567 | 0.083607486 | 0.369249746 |
| 0.546022809 | -1.73005637 | 0.083620204 | 0.369257069 |
| 0.108848449 | -1.730016607 | 0.083627308 | 0.369257069 |
| 1.999857651 | 1.729926979 | 0.083643322 | 0.369284774 |
| 0.365786368 | -1.729873261 | 0.083652921 | 0.369284774 |
| 0.641142154 | 1.729829004 | 0.083660831 | 0.369284774 |
| 0.310663811 | -1.729502545 | 0.083719191 | 0.369486752 |
| 0.144225189 | 1.729471384 | 0.083724764 | 0.369486752 |
| 0.165214074 | -1.729102462 | 0.083790759 | 0.369737862 |
| 0.1085912 | -1.728943329 | 0.083819238 | 0.369823396 |
| 1.409521451 | -1.728824152 | 0.083840572 | 0.369825856 |
| 0.183170844 | 1.728754919 | 0.083852968 | 0.369825856 |
| 1.010081481 | -1.7287369 | 0.083856194 | 0.369825856 |
| 0.220005014 | -1.728730298 | 0.083857376 | 0.369825856 |
| 0.121781118 | 1.72868618 | 0.083865276 | 0.369825856 |
| 0.207454483 | 1.728551738 | 0.083889354 | 0.369891914 |
| 0.190736159 | 1.72848942 | 0.083900516 | 0.369901018 |
| 0.285372408 | 1.72841005 | 0.083914735 | 0.369923593 |

| | | | |
|---|---|---|---|
| 0.663077354 | -1.72833998 | 0.083927289 | 0.369938826 |
| 2.996682379 | -1.728181965 | 0.083955606 | 0.369983437 |
| 1.781560323 | -1.728181944 | 0.08395561 | 0.369983437 |
| 0.423226927 | -1.728004149 | 0.08398748 | 0.370058536 |
| 0.763078945 | -1.727985329 | 0.083990855 | 0.370058536 |
| 0.10055575 | -1.727828595 | 0.084018959 | 0.370118395 |
| 0.275998634 | -1.727808031 | 0.084022647 | 0.370118395 |
| 0.472124392 | 1.727012499 | 0.084165419 | 0.370707139 |
| 0.080291943 | -1.726936699 | 0.084179033 | 0.370726939 |
| 0.176110004 | -1.726860834 | 0.08419266 | 0.370746796 |
| 0.518877396 | 1.72680523 | 0.084202649 | 0.370750628 |
| 0.117030253 | 1.726670669 | 0.084226826 | 0.370807964 |
| 0.500375177 | 1.726631244 | 0.084233911 | 0.370807964 |
| 0.314003471 | 1.726507927 | 0.084256074 | 0.37083901 |
| 0.481270492 | -1.726479253 | 0.084261229 | 0.37083901 |
| 0.173207179 | -1.726439769 | 0.084268326 | 0.37083901 |
| 0.134568905 | 1.726354683 | 0.084283623 | 0.370866186 |
| 0.329429072 | 1.726197676 | 0.084311856 | 0.37095027 |
| 0.332501686 | -1.725595443 | 0.08442022 | 0.371386853 |
| 0.522691702 | 1.725485205 | 0.084440068 | 0.37143398 |
| 0.48204972 | -1.725306336 | 0.084472281 | 0.371535481 |
| 2.305178039 | 1.72508599 | 0.084511977 | 0.371669871 |
| 0.191673298 | -1.724968894 | 0.084533078 | 0.371695223 |
| 0.155312094 | 1.724952542 | 0.084536025 | 0.371695223 |
| 0.211514494 | 1.724676029 | 0.084585873 | 0.371771158 |
| 0.555060939 | -1.724630665 | 0.084594053 | 0.371771158 |
| 0.666504463 | 1.724627407 | 0.084594641 | 0.371771158 |
| 0.082639817 | 1.72450737 | 0.08461629 | 0.371771158 |
| 0.21078225 | -1.724450015 | 0.084626635 | 0.371771158 |
| 0.21078225 | -1.724450015 | 0.084626635 | 0.371771158 |
| 0.21078225 | -1.724450015 | 0.084626635 | 0.371771158 |
| 0.21078225 | -1.724450015 | 0.084626635 | 0.371771158 |
| 0.290939165 | -1.724400372 | 0.084635591 | 0.371771158 |
| 0.368981561 | 1.724149254 | 0.084680902 | 0.371930013 |
| 0.659464818 | -1.724074812 | 0.084694339 | 0.371948846 |
| 0.113372128 | 1.72396853 | 0.084713524 | 0.371992923 |
| 0.329807269 | 1.723618777 | 0.084776687 | 0.372230078 |
| 0.680580981 | 1.723526576 | 0.084793343 | 0.372263012 |
| 0.253245325 | -1.72332586 | 0.084829614 | 0.372344453 |
| 0.439453557 | -1.723322563 | 0.08483021 | 0.372344453 |
| 0.233481125 | -1.723174219 | 0.084857024 | 0.372368701 |
| 0.239302525 | 1.723118917 | 0.084867023 | 0.372368701 |
| 0.228755659 | -1.723091806 | 0.084871924 | 0.372368701 |
| 0.330679405 | -1.723068348 | 0.084876166 | 0.372368701 |
| 0.204138108 | 1.723038699 | 0.084881527 | 0.372368701 |

| | | | |
|---|---|---|---|
| 0.058044388 | 1.722805492 | 0.084923705 | 0.372513541 |
| 0.76011856 | -1.7225394 | 0.084971852 | 0.372675699 |
| 0.114454283 | 1.722499874 | 0.084979006 | 0.372675699 |
| 0.468090392 | 1.722285823 | 0.085017755 | 0.372765397 |
| 0.138544326 | 1.722285598 | 0.085017795 | 0.372765397 |
| 0.194419773 | -1.722037467 | 0.085062732 | 0.372922206 |
| 1.869118471 | 1.721812284 | 0.085103529 | 0.373060838 |
| 1.090415837 | -1.721580942 | 0.085145458 | 0.373204401 |
| 0.087243871 | 1.721486917 | 0.085162504 | 0.373232531 |
| 0.730222862 | -1.721444279 | 0.085170235 | 0.373232531 |
| 0.226844414 | 1.721183199 | 0.085217586 | 0.373399784 |
| 0.194865406 | -1.721105264 | 0.085231724 | 0.373421492 |
| 0.059504226 | 1.721027488 | 0.085245836 | 0.373443078 |
| 1.41741745 | 1.7208716 | 0.085274126 | 0.373489914 |
| 0.260666061 | 1.720867338 | 0.0852749 | 0.373489914 |
| 0.390445585 | 1.720748685 | 0.085296438 | 0.373544008 |
| 0.531362143 | 1.720501127 | 0.085341389 | 0.373670696 |
| 0.145957817 | 1.720488141 | 0.085343748 | 0.373670696 |
| 0.111185273 | 1.720341693 | 0.085370349 | 0.37374692 |
| 0.724409006 | 1.720030177 | 0.085426956 | 0.373940101 |
| 0.235006486 | -1.719997647 | 0.085432869 | 0.373940101 |
| 0.276734828 | -1.719872383 | 0.085455642 | 0.373999513 |
| 0.087488023 | 1.719784231 | 0.08547167 | 0.3740294 |
| 0.380514684 | -1.719118238 | 0.085592845 | 0.374519358 |
| 0.148541392 | 1.719032869 | 0.085608387 | 0.374547057 |
| 0.211464789 | 1.718949431 | 0.08562358 | 0.374573222 |
| 0.468432779 | -1.718789091 | 0.085652783 | 0.37466066 |
| 0.111957094 | 1.718712317 | 0.085666768 | 0.374681525 |
| 0.912964107 | -1.71862844 | 0.08568205 | 0.374708054 |
| 0.572488519 | -1.718575304 | 0.085691732 | 0.374710091 |
| 0.087846339 | -1.71852094 | 0.085701638 | 0.37471311 |
| 0.532620162 | 1.718301577 | 0.085741622 | 0.374847619 |
| 0.95932908 | 1.7182069 | 0.085758883 | 0.374882774 |
| 0.377770303 | -1.718144224 | 0.085770312 | 0.374892426 |
| 0.256978215 | 1.718081098 | 0.085781824 | 0.37490244 |
| 0.279221527 | 1.717836154 | 0.085826505 | 0.375057399 |
| 0.186110051 | 1.717783064 | 0.085836192 | 0.375059418 |
| 0.375616881 | 1.717649625 | 0.085860543 | 0.375125505 |
| 0.553634965 | -1.717573534 | 0.085874431 | 0.375145871 |
| 0.602414131 | -1.717369471 | 0.085911686 | 0.375268299 |
| 0.167341656 | -1.717110425 | 0.085958998 | 0.375434626 |
| 0.323730927 | 1.716937294 | 0.08599063 | 0.375511717 |
| 0.123236844 | -1.716912721 | 0.08599512 | 0.375511717 |
| 0.82331139 | -1.716721939 | 0.08602999 | 0.375623638 |
| 0.18611331 | -1.716585112 | 0.086055005 | 0.375692514 |

| | | | |
|---|---|---|---|
| 0.560548867 | -1.716528805 | 0.086065301 | 0.375697122 |
| 0.553484144 | 1.716138954 | 0.086136613 | 0.375968053 |
| 0.401494581 | -1.716044544 | 0.08615389 | 0.376003097 |
| 0.104110388 | 1.715918337 | 0.08617699 | 0.376063546 |
| 0.680773582 | 1.715718481 | 0.086213581 | 0.376160553 |
| 1.434716667 | -1.715695858 | 0.086217723 | 0.376160553 |
| 0.565245784 | -1.715619537 | 0.0862317 | 0.376181166 |
| 0.254821535 | 1.715338106 | 0.086283256 | 0.376365693 |
| 0.357024292 | -1.715213948 | 0.086306009 | 0.376424554 |
| 0.210564029 | -1.715127629 | 0.08632183 | 0.376453176 |
| 0.497805587 | -1.714945135 | 0.086355286 | 0.376503955 |
| 0.917572879 | -1.714902857 | 0.086363039 | 0.376503955 |
| 1.039019532 | -1.714863762 | 0.086370208 | 0.376503955 |
| 0.126216569 | -1.71486209 | 0.086370515 | 0.376503955 |
| 0.224468593 | 1.714680134 | 0.086403888 | 0.376602682 |
| 0.395705714 | 1.714637613 | 0.086411688 | 0.376602682 |
| 0.252793551 | -1.714356013 | 0.086463362 | 0.376787499 |
| 0.388081001 | 1.71427965 | 0.086477379 | 0.376808195 |
| 0.309919876 | -1.714215474 | 0.08648916 | 0.376819146 |
| 0.167476478 | 1.71408782 | 0.086512598 | 0.376879924 |
| 0.749349848 | -1.71402726 | 0.08652372 | 0.376879924 |
| 0.124495743 | 1.713935758 | 0.086540525 | 0.376879924 |
| 1.501421536 | -1.713918273 | 0.086543737 | 0.376879924 |
| 0.563725952 | -1.713887128 | 0.086549458 | 0.376879924 |
| 2.367104201 | -1.713727403 | 0.086578802 | 0.376883579 |
| 0.493018764 | -1.713717241 | 0.086580669 | 0.376883579 |
| 0.072697404 | 1.713686592 | 0.086586301 | 0.376883579 |
| 0.734730085 | -1.713679786 | 0.086587551 | 0.376883579 |
| 0.116491411 | 1.7136303 | 0.086596645 | 0.376883579 |
| 0.389876151 | -1.713558795 | 0.086609787 | 0.376900428 |
| 0.148259495 | 1.713215207 | 0.086672955 | 0.377134953 |
| 1.114274085 | -1.713054141 | 0.08670258 | 0.377223487 |
| 0.15411722 | 1.712866111 | 0.086737174 | 0.377333621 |
| 0.786418172 | 1.712410713 | 0.086821006 | 0.377657908 |
| 0.143287628 | -1.712236777 | 0.086853043 | 0.377756847 |
| 0.483664348 | -1.712101358 | 0.086877991 | 0.37782494 |
| 0.454080028 | 1.712019234 | 0.086893124 | 0.377850335 |
| 1.037513147 | -1.711868791 | 0.086920851 | 0.377930486 |
| 0.14730613 | 1.711792638 | 0.086934889 | 0.377951104 |
| 0.561471361 | -1.711734162 | 0.08694567 | 0.377957559 |
| 0.174866127 | -1.71113444 | 0.087056298 | 0.378398007 |
| 0.090634214 | 1.711063733 | 0.087069348 | 0.378414277 |
| 0.66816182 | -1.710616024 | 0.087152019 | 0.37873309 |
| 0.114765537 | 1.71047365 | 0.087178322 | 0.378806905 |
| 0.756138374 | 1.710339496 | 0.087203112 | 0.378874133 |

| | | | |
|---|---|---|---|
| 0.130094066 | -1.710025128 | 0.087261227 | 0.379025359 |
| 0.159379846 | 1.710015865 | 0.087262939 | 0.379025359 |
| 0.783394858 | -1.709959184 | 0.087273421 | 0.379025359 |
| 1.210899929 | 1.709949521 | 0.087275208 | 0.379025359 |
| 0.610188001 | -1.709823573 | 0.087298503 | 0.379086032 |
| 0.27244299 | -1.709751764 | 0.087311786 | 0.379103225 |
| 0.412989409 | 1.709507736 | 0.08735694 | 0.379241949 |
| 0.380396002 | 1.709427889 | 0.087371719 | 0.379241949 |
| 0.380396002 | 1.709427889 | 0.087371719 | 0.379241949 |
| 0.315377001 | 1.70917041 | 0.087419388 | 0.379408357 |
| 0.111709156 | 1.709011774 | 0.087448769 | 0.379494308 |
| 0.512346871 | 1.708919329 | 0.087465894 | 0.379494308 |
| 1.35209878 | 1.708912311 | 0.087467194 | 0.379494308 |
| 0.658948647 | 1.708720866 | 0.087502667 | 0.379607708 |
| 0.299855239 | 1.708414509 | 0.087559457 | 0.379813549 |
| 0.092044433 | -1.708206163 | 0.087598095 | 0.379940619 |
| 0.432342162 | -1.707854529 | 0.087663338 | 0.380161778 |
| 0.149304378 | -1.707830567 | 0.087667786 | 0.380161778 |
| 0.305958714 | -1.707463635 | 0.087735911 | 0.380416624 |
| 0.477781484 | 1.707215501 | 0.087782005 | 0.380515306 |
| 0.586048336 | -1.707187158 | 0.087787271 | 0.380515306 |
| 1.114665654 | 1.707161156 | 0.087792103 | 0.380515306 |
| 0.617679863 | 1.707139611 | 0.087796106 | 0.380515306 |
| 0.490543496 | -1.706942568 | 0.087832728 | 0.38059738 |
| 0.113866296 | -1.706936989 | 0.087833765 | 0.38059738 |
| 0.254480719 | 1.706726069 | 0.087872979 | 0.380665291 |
| 0.247605237 | -1.706706358 | 0.087876645 | 0.380665291 |
| 0.304085612 | -1.706701624 | 0.087877525 | 0.380665291 |
| 0.166491819 | 1.706535886 | 0.087908351 | 0.380758254 |
| 0.177742456 | -1.706354073 | 0.087942176 | 0.380864188 |
| 0.927000284 | -1.706164322 | 0.087977489 | 0.380976544 |
| 1.421981219 | 1.706101614 | 0.087989162 | 0.380986512 |
| 0.292389244 | -1.705407033 | 0.088118538 | 0.381504209 |
| 0.09268995 | -1.705357887 | 0.088127697 | 0.381504209 |
| 0.195622736 | 1.705308655 | 0.088136874 | 0.381504209 |
| 0.096228142 | 1.705233376 | 0.088150908 | 0.381524335 |
| 0.087023283 | 1.705093821 | 0.088176928 | 0.381596331 |
| 0.155689155 | -1.704923579 | 0.088208678 | 0.381693107 |
| 0.420365234 | -1.704764075 | 0.088238434 | 0.381781234 |
| 0.229496831 | 1.704618461 | 0.088265606 | 0.381858162 |
| 1.106788012 | 1.704508397 | 0.088286149 | 0.381906398 |
| 1.773941263 | 1.704423238 | 0.088302046 | 0.381934529 |
| 0.567426851 | -1.704249031 | 0.088334573 | 0.381943397 |
| 0.295474775 | -1.704240937 | 0.088336084 | 0.381943397 |
| 1.396409165 | 1.704234635 | 0.088337261 | 0.381943397 |

| | | | |
|---|---|---|---|
| 0.305380051 | 1.704211014 | 0.088341672 | 0.381943397 |
| 0.146943565 | 1.703995984 | 0.088381838 | 0.382042968 |
| 0.327495373 | 1.703987109 | 0.088383496 | 0.382042968 |
| 0.174711773 | 1.7033166 | 0.088508836 | 0.382544089 |
| 0.313519938 | -1.703149844 | 0.08854003 | 0.382638238 |
| 0.479151989 | -1.702597764 | 0.088643369 | 0.383024985 |
| 0.082365816 | 1.7025711 | 0.088648362 | 0.383024985 |
| 1.394528247 | 1.702494496 | 0.088662709 | 0.383046269 |
| 0.442242208 | -1.702107258 | 0.088735264 | 0.383318991 |
| 0.298298725 | -1.702043642 | 0.088747187 | 0.383329772 |
| 0.400998423 | -1.700705469 | 0.088998308 | 0.384373613 |
| 0.447788679 | -1.700585751 | 0.089020802 | 0.384429926 |
| 0.120603003 | 1.700362532 | 0.089062755 | 0.384570252 |
| 0.242506192 | 1.700161968 | 0.089100464 | 0.384692222 |
| 0.441195666 | -1.699809834 | 0.089166701 | 0.384937326 |
| 0.675381395 | -1.699594439 | 0.089207237 | 0.385071435 |
| 0.833252205 | -1.699484484 | 0.089227936 | 0.385108324 |
| 0.158496957 | -1.699448413 | 0.089234727 | 0.385108324 |
| 0.769114385 | 1.699344751 | 0.089254245 | 0.385151677 |
| 0.182257128 | 1.699166291 | 0.089287856 | 0.385255825 |
| 0.078289228 | -1.699071062 | 0.089305795 | 0.38529234 |
| 1.477859125 | 1.698961635 | 0.089326413 | 0.385340401 |
| 0.302607411 | -1.698705869 | 0.089374617 | 0.385507445 |
| 0.24222263 | -1.698189259 | 0.089472047 | 0.385886761 |
| 2.343700633 | 1.698000509 | 0.089507666 | 0.385980361 |
| 0.182619713 | -1.697933206 | 0.089520369 | 0.385980361 |
| 1.147428483 | -1.697907892 | 0.089525147 | 0.385980361 |
| 0.361235404 | -1.697835509 | 0.089538812 | 0.385980361 |
| 0.431648797 | -1.697822775 | 0.089541216 | 0.385980361 |
| 0.181900233 | 1.697746469 | 0.089555623 | 0.38600154 |
| 0.242981841 | -1.697577732 | 0.089587489 | 0.386097956 |
| 0.304562224 | 1.697514465 | 0.089599439 | 0.38610853 |
| 0.247861524 | -1.697373247 | 0.089626117 | 0.386182564 |
| 0.21685372 | 1.697028423 | 0.089691287 | 0.386422417 |
| 2.465203497 | 1.69693261 | 0.089709402 | 0.386459511 |
| 0.404193149 | 1.696862624 | 0.089722636 | 0.386475572 |
| 0.17490886 | -1.6967487 | 0.089744181 | 0.386527428 |
| 0.20031342 | -1.696328112 | 0.089823759 | 0.38680936 |
| 0.147254113 | 1.69630218 | 0.089828668 | 0.38680936 |
| 0.633747352 | -1.696187847 | 0.089850311 | 0.386861586 |
| 1.85329335 | 1.69579832 | 0.089924081 | 0.387138212 |
| 0.967668928 | -1.695666846 | 0.089948991 | 0.387198726 |
| 0.238787563 | -1.695623611 | 0.089957183 | 0.387198726 |
| 0.304716543 | -1.695482442 | 0.089983938 | 0.387272887 |
| 0.201203587 | 1.695233685 | 0.090031099 | 0.387434846 |

| | | | |
|---|---|---|---|
| 0.086077925 | 1.695138499 | 0.09004915 | 0.387456708 |
| 0.30889924 | -1.695106399 | 0.090055238 | 0.387456708 |
| 0.18943198 | -1.694817986 | 0.090109954 | 0.387651098 |
| 0.129261609 | -1.69466933 | 0.090138167 | 0.387731443 |
| 1.850283596 | -1.694369063 | 0.090195174 | 0.387935619 |
| 0.088094024 | 1.694293095 | 0.090209602 | 0.387956632 |
| 0.534828462 | -1.694229031 | 0.09022177 | 0.387967926 |
| 0.119550446 | -1.694042773 | 0.090257156 | 0.388079043 |
| 0.168187488 | -1.693887264 | 0.090286708 | 0.388102733 |
| 0.09240885 | 1.693844134 | 0.090294905 | 0.388102733 |
| 0.125910424 | 1.693802204 | 0.090302875 | 0.388102733 |
| 0.110957956 | -1.693754196 | 0.090312001 | 0.388102733 |
| 0.160339215 | 1.693717619 | 0.090318955 | 0.388102733 |
| 0.141791404 | -1.693712444 | 0.090319939 | 0.388102733 |
| 0.14250469 | 1.693643521 | 0.090333043 | 0.388118023 |
| 0.364128456 | -1.693485776 | 0.09036304 | 0.388205884 |
| 0.079317533 | 1.693115327 | 0.090433517 | 0.388467612 |
| 0.220941922 | -1.693034545 | 0.090448892 | 0.38849261 |
| 0.125843507 | 1.692903698 | 0.090473799 | 0.388533275 |
| 0.539250314 | -1.692861759 | 0.090481784 | 0.388533275 |
| 0.199905335 | -1.692770694 | 0.090499123 | 0.388533275 |
| 0.564373417 | -1.692759392 | 0.090501275 | 0.388533275 |
| 0.126413807 | -1.692733844 | 0.09050614 | 0.388533275 |
| 0.395222206 | 1.69254719 | 0.09054169 | 0.388609487 |
| 0.561302715 | -1.692503997 | 0.090549919 | 0.388609487 |
| 0.167339397 | 1.692490094 | 0.090552567 | 0.388609487 |
| 0.118759251 | 1.691892586 | 0.090666456 | 0.389057178 |
| 0.213008754 | 1.691665959 | 0.090709682 | 0.389196631 |
| 0.071990813 | 1.691621843 | 0.090718099 | 0.389196631 |
| 0.166658546 | 1.691410566 | 0.090758416 | 0.389328515 |
| 1.791961309 | 1.691164085 | 0.090805468 | 0.389489264 |
| 0.168786025 | -1.691055871 | 0.090826132 | 0.389528867 |
| 0.52996165 | 1.691015394 | 0.090833863 | 0.389528867 |
| 0.125503384 | -1.690954586 | 0.090845477 | 0.389537585 |
| 0.467421853 | -1.690745834 | 0.090885356 | 0.389667491 |
| 0.333591369 | 1.690659274 | 0.090901897 | 0.389669068 |
| 0.688262522 | -1.6906436 | 0.090904892 | 0.389669068 |
| 0.255799105 | -1.690563166 | 0.090920265 | 0.389693877 |
| 0.148849294 | -1.690398892 | 0.090951667 | 0.389752015 |
| 0.408331423 | -1.690348808 | 0.090961243 | 0.389752015 |
| 0.206259297 | 1.690341775 | 0.090962587 | 0.389752015 |
| 0.092968582 | 1.69002594 | 0.091022992 | 0.389969738 |
| 0.295368191 | -1.689844514 | 0.091057705 | 0.390077355 |
| 0.259815351 | -1.689574116 | 0.091109461 | 0.390257952 |
| 0.613503284 | -1.689270288 | 0.091167645 | 0.390466037 |

| | | | |
|---|---|---|---|
| 0.726357012 | -1.688838771 | 0.091250332 | 0.39076273 |
| 0.12489619 | -1.688791848 | 0.091259327 | 0.39076273 |
| 0.411342305 | 1.688698324 | 0.091277257 | 0.39076273 |
| 0.594271087 | -1.688607798 | 0.091294615 | 0.39076273 |
| 0.411931835 | -1.688560211 | 0.091303741 | 0.39076273 |
| 0.094905624 | -1.68844697 | 0.091325461 | 0.39076273 |
| 0.20155216 | 1.688335051 | 0.091346931 | 0.39076273 |
| 0.451016011 | -1.688319692 | 0.091349877 | 0.39076273 |
| 0.195239616 | -1.688316603 | 0.09135047 | 0.39076273 |
| 0.197813374 | -1.688302049 | 0.091353262 | 0.39076273 |
| 0.282195215 | 1.688287808 | 0.091355994 | 0.39076273 |
| 0.186575225 | 1.688280089 | 0.091357475 | 0.39076273 |
| 0.101760115 | -1.688257237 | 0.09136186 | 0.39076273 |
| 0.199572638 | -1.688085558 | 0.091394806 | 0.390862526 |
| 0.36427591 | 1.687896113 | 0.091431173 | 0.390976928 |
| 0.213477511 | -1.687789158 | 0.09145171 | 0.391022883 |
| 0.095227654 | -1.687703343 | 0.09146819 | 0.391022883 |
| 0.399502764 | 1.687689899 | 0.091470772 | 0.391022883 |
| 0.36820914 | -1.687231065 | 0.09155893 | 0.391358598 |
| 0.205251246 | 1.687154842 | 0.091573582 | 0.391380079 |
| 0.13190631 | 1.686930554 | 0.091616706 | 0.391523233 |
| 0.103528132 | 1.686687916 | 0.091663377 | 0.391681511 |
| 0.09854921 | -1.686602396 | 0.091679831 | 0.391709454 |
| 0.422305036 | -1.686553785 | 0.091689185 | 0.391709454 |
| 0.172130939 | -1.686442894 | 0.091710525 | 0.39175946 |
| 0.137182587 | -1.686358846 | 0.091726703 | 0.391787403 |
| 0.353861611 | -1.686271354 | 0.091743546 | 0.391818182 |
| 0.092346792 | 1.685682443 | 0.09185698 | 0.392261433 |
| 0.292142655 | -1.685614348 | 0.091870104 | 0.392266521 |
| 0.254528354 | -1.685576143 | 0.091877468 | 0.392266521 |
| 0.342752172 | -1.685479866 | 0.091896026 | 0.39230456 |
| 0.436238819 | -1.68521314 | 0.091947457 | 0.392482908 |
| 0.611704365 | 1.685125826 | 0.091964298 | 0.392493281 |
| 1.991807205 | -1.685100444 | 0.091969194 | 0.392493281 |
| 0.2990466 | 1.684915182 | 0.092004937 | 0.392604611 |
| 0.363480906 | 1.684646922 | 0.092056713 | 0.392784324 |
| 0.189928359 | 1.684453563 | 0.092094047 | 0.392902387 |
| 0.095079479 | -1.683555284 | 0.092267647 | 0.39359297 |
| 0.101814038 | 1.683439558 | 0.092290031 | 0.39359297 |
| 0.230633722 | 1.683419377 | 0.092293935 | 0.39359297 |
| 0.244250931 | 1.683415744 | 0.092294638 | 0.39359297 |
| 0.685371921 | 1.683284796 | 0.092319972 | 0.39365972 |
| 0.20536463 | -1.682925875 | 0.092389442 | 0.393914632 |
| 0.661890653 | -1.682772404 | 0.092419159 | 0.393966633 |
| 0.09966026 | 1.682686266 | 0.092435842 | 0.393966633 |

| | | | |
| ---: | ---: | ---: | ---: |
| 0.203002125 | 1.682677266 | 0.092437585 | 0.393966633 |
| 0.325674444 | -1.682662746 | 0.092440397 | 0.393966633 |
| 0.401761201 | -1.682273732 | 0.092515772 | 0.394236299 |
| 0.63245405 | 1.682227233 | 0.092524785 | 0.394236299 |
| 0.102161899 | 1.682186088 | 0.092532761 | 0.394236299 |
| 0.702179342 | 1.682062179 | 0.092556783 | 0.394297328 |
| 0.160219801 | 1.681995221 | 0.092569767 | 0.394311322 |
| 0.093302794 | 1.681692154 | 0.09262855 | 0.394520385 |
| 0.101508216 | 1.681607835 | 0.09264491 | 0.394548734 |
| 0.178324838 | 1.681457742 | 0.092674038 | 0.394619124 |
| 0.106173108 | 1.681370767 | 0.09269092 | 0.394619124 |
| 0.219967982 | 1.681319454 | 0.092700881 | 0.394619124 |
| 0.529014058 | -1.681284348 | 0.092707697 | 0.394619124 |
| 0.212518171 | -1.68127265 | 0.092709968 | 0.394619124 |
| 0.238334139 | -1.680920477 | 0.092778362 | 0.394868904 |
| 0.126977174 | -1.680827863 | 0.092796355 | 0.394897156 |
| 1.997766129 | -1.680786327 | 0.092804425 | 0.394897156 |
| 1.025028504 | 1.680523731 | 0.092855461 | 0.395072974 |
| 0.600939227 | 1.680422131 | 0.092875213 | 0.395110875 |
| 2.370839787 | -1.680342022 | 0.092890789 | 0.395110875 |
| 0.378194608 | 1.680327966 | 0.092893523 | 0.395110875 |
| 0.172420265 | -1.679981946 | 0.092960828 | 0.395355791 |
| 0.180054697 | 1.679667049 | 0.093022114 | 0.39556844 |
| 0.435812641 | -1.679625067 | 0.093030287 | 0.39556844 |
| 1.876181342 | -1.678945336 | 0.093162698 | 0.396090031 |
| 0.320326527 | -1.678843858 | 0.093182479 | 0.396114909 |
| 0.295992536 | 1.678815358 | 0.093188035 | 0.396114909 |
| 0.41449788 | 1.678733462 | 0.093204001 | 0.396141364 |
| 0.175199223 | -1.67866935 | 0.093216503 | 0.396153085 |
| 0.837795289 | -1.678510099 | 0.093247561 | 0.396243658 |
| 0.599474431 | 1.678427152 | 0.093263741 | 0.396270997 |
| 0.350772716 | -1.678255456 | 0.09329724 | 0.39637191 |
| 0.100393715 | -1.678153971 | 0.093317045 | 0.396414629 |
| 0.181726486 | -1.677790194 | 0.093388064 | 0.396674877 |
| 0.097009893 | -1.677607672 | 0.093423714 | 0.39678485 |
| 1.395378822 | -1.677288545 | 0.093486071 | 0.39699568 |
| 0.259709757 | 1.677253696 | 0.093492883 | 0.39699568 |
| 0.111324809 | 1.677049301 | 0.093532842 | 0.39712388 |
| 0.138036468 | 1.67685498 | 0.093570843 | 0.397208282 |
| 0.365105844 | -1.676847741 | 0.093572259 | 0.397208282 |
| 0.115858111 | 1.676794935 | 0.093582589 | 0.397210657 |
| 0.431945748 | 1.676689478 | 0.093603219 | 0.39721675 |
| 0.408414409 | -1.676687719 | 0.093603563 | 0.39721675 |
| 0.402944491 | 1.676596272 | 0.093621456 | 0.397251217 |
| 0.231211114 | -1.676543393 | 0.093631804 | 0.397253667 |

| | | | |
|---|---|---|---|
| 0.602950824 | 1.67637263 | 0.093665227 | 0.397328803 |
| 0.554061886 | 1.676353056 | 0.093669058 | 0.397328803 |
| 0.279218188 | -1.67624408 | 0.093690393 | 0.397377843 |
| 0.09305784 | -1.676118177 | 0.093715047 | 0.397431203 |
| 0.237632733 | -1.676079999 | 0.093722524 | 0.397431203 |
| 0.265695296 | 1.676014219 | 0.093735407 | 0.397434201 |
| 0.54620183 | -1.675944124 | 0.093749138 | 0.397434201 |
| 0.228668313 | 1.675926675 | 0.093752556 | 0.397434201 |
| 0.436877816 | 1.675782788 | 0.093780747 | 0.397449907 |
| 0.457650061 | 1.67578189 | 0.093780923 | 0.397449907 |
| 0.177977952 | -1.675708894 | 0.093795227 | 0.397449907 |
| 0.135850131 | 1.675708201 | 0.093795363 | 0.397449907 |
| 0.397934923 | 1.675469132 | 0.093842223 | 0.397566983 |
| 0.145498198 | -1.67546747 | 0.093842548 | 0.397566983 |
| 0.308751749 | 1.675344415 | 0.093866676 | 0.397612599 |
| 0.077525382 | -1.675265298 | 0.093882191 | 0.397612599 |
| 0.287355448 | -1.675262936 | 0.093882654 | 0.397612599 |
| 1.846584318 | 1.675025399 | 0.093929248 | 0.39770551 |
| 0.589978721 | 1.675019107 | 0.093930483 | 0.39770551 |
| 0.494559637 | -1.675001501 | 0.093933937 | 0.39770551 |
| 0.352046368 | -1.674439431 | 0.094044269 | 0.398131183 |
| 0.148751401 | 1.674230822 | 0.094085244 | 0.398263182 |
| 0.996856533 | 1.674084058 | 0.09411408 | 0.398327865 |
| 0.185835949 | 1.674053328 | 0.094120119 | 0.398327865 |
| 0.816291268 | -1.673870409 | 0.094156071 | 0.39842447 |
| 0.165613446 | -1.673837478 | 0.094162544 | 0.39842447 |
| 0.214558009 | -1.673527023 | 0.094223591 | 0.398641288 |
| 0.104675617 | 1.673377935 | 0.094252919 | 0.398723876 |
| 0.151942726 | 1.673277099 | 0.094272759 | 0.39873081 |
| 0.232517231 | -1.67324399 | 0.094279274 | 0.39873081 |
| 0.297103388 | 1.673220081 | 0.094283979 | 0.39873081 |
| 0.21250022 | -1.673075822 | 0.094312371 | 0.398809398 |
| 0.165584279 | -1.672940004 | 0.094339107 | 0.398880972 |
| 0.345213764 | -1.672785566 | 0.094369517 | 0.398968061 |
| 1.42752563 | -1.672528945 | 0.094420065 | 0.399140259 |
| 0.747665583 | 1.6724499 | 0.094435639 | 0.399164593 |
| 0.08244183 | -1.672205519 | 0.094483803 | 0.399326658 |
| 0.321966084 | 1.672069031 | 0.094510711 | 0.399398864 |
| 0.233037823 | -1.671829187 | 0.09455801 | 0.399557218 |
| 0.595407883 | 1.671616117 | 0.094600045 | 0.399681262 |
| 0.13316536 | 1.671580736 | 0.094607026 | 0.399681262 |
| 0.124100734 | 1.67146526 | 0.094629815 | 0.399691587 |
| 0.356973203 | -1.671438015 | 0.094635192 | 0.399691587 |
| 0.065141525 | -1.671388188 | 0.094645028 | 0.399691587 |
| 0.528524926 | 1.671358052 | 0.094650976 | 0.399691587 |

| | | | |
|---|---|---|---|
| 0.228835622 | 1.671319317 | 0.094658623 | 0.399691587 |
| 0.229609102 | -1.671242017 | 0.094673884 | 0.399714515 |
| 0.315406545 | 1.671126672 | 0.09469666 | 0.399769163 |
| 0.079334019 | -1.671069551 | 0.094707941 | 0.399775276 |
| 1.756760985 | 1.67087273 | 0.094746819 | 0.399897868 |
| 2.339678632 | -1.670773813 | 0.094766363 | 0.399938839 |
| 0.265517489 | 1.670552049 | 0.09481019 | 0.400082275 |
| 0.108289812 | 1.670421986 | 0.094835903 | 0.400149246 |
| 0.383109058 | -1.670277599 | 0.094864453 | 0.400228176 |
| 0.421068039 | 1.670205878 | 0.094878637 | 0.400246487 |
| 0.393637311 | -1.670067482 | 0.094906013 | 0.400283574 |
| 0.166152773 | 1.67006189 | 0.094907119 | 0.400283574 |
| 0.271637635 | -1.669954675 | 0.094928332 | 0.400331512 |
| 0.239660996 | 1.669894986 | 0.094940143 | 0.400332871 |
| 0.86526143 | 1.669810834 | 0.094956796 | 0.400332871 |
| 0.512784388 | 1.669803777 | 0.094958193 | 0.400332871 |
| 0.264835646 | 1.669696412 | 0.094979444 | 0.400358087 |
| 0.758638306 | -1.669670324 | 0.094984608 | 0.400358087 |
| 0.426421211 | -1.669587524 | 0.095001001 | 0.400358087 |
| 0.181354651 | -1.669574587 | 0.095003562 | 0.400358087 |
| 0.371504686 | -1.669247603 | 0.09506832 | 0.400583067 |
| 0.467193214 | 1.669202062 | 0.095077342 | 0.400583067 |
| 1.847545519 | -1.669155803 | 0.095086506 | 0.400583067 |
| 0.48267029 | -1.668854668 | 0.095146185 | 0.400792956 |
| 0.227231401 | -1.668774852 | 0.095162008 | 0.400808038 |
| 0.137972159 | 1.668737157 | 0.095169482 | 0.400808038 |
| 2.344301227 | -1.668594991 | 0.095197672 | 0.40087217 |
| 0.991775132 | -1.668533728 | 0.095209822 | 0.40087217 |
| 0.820940807 | -1.668511209 | 0.095214289 | 0.40087217 |
| 0.751409658 | 1.668222875 | 0.095271492 | 0.401066368 |
| 0.164531625 | -1.668132368 | 0.095289453 | 0.401066368 |
| 0.203966695 | -1.668129576 | 0.095290007 | 0.401066368 |
| 0.930603876 | 1.667893619 | 0.095336847 | 0.401221976 |
| 0.372341228 | -1.667805909 | 0.095354263 | 0.401253737 |
| 0.662844623 | 1.667675886 | 0.095380085 | 0.401320862 |
| 0.266630039 | 1.667584659 | 0.095398206 | 0.401355572 |
| 1.194944334 | 1.6672693 | 0.095460868 | 0.40157765 |
| 0.362292025 | -1.667199166 | 0.095474809 | 0.401583895 |
| 0.265301155 | -1.667162449 | 0.095482107 | 0.401583895 |
| 0.346112319 | 1.666514913 | 0.0956109 | 0.402083988 |
| 1.930938186 | -1.666150155 | 0.095683511 | 0.402347729 |
| 0.310236433 | -1.66607254 | 0.095698967 | 0.402371107 |
| 0.128462369 | -1.66585487 | 0.095742324 | 0.402487579 |
| 0.250684349 | 1.665834075 | 0.095746467 | 0.402487579 |
| 2.098405476 | -1.665568608 | 0.095799368 | 0.402655044 |

| | | | |
|---|---|---|---|
| 0.14083326 | -1.665528855 | 0.095807292 | 0.402655044 |
| 0.401393646 | 1.665485093 | 0.095816015 | 0.402655044 |
| 0.335437673 | 1.665297624 | 0.095853392 | 0.402770486 |
| 0.100126907 | 1.665125652 | 0.09588769 | 0.402872966 |
| 0.112007868 | 1.664392367 | 0.096034044 | 0.403446106 |
| 0.094620192 | 1.664342776 | 0.096043949 | 0.403446106 |
| 0.358029736 | -1.664289909 | 0.096054508 | 0.403448779 |
| 0.769215111 | 1.664234639 | 0.096065548 | 0.403453473 |
| 0.205124961 | -1.664108599 | 0.096090729 | 0.403478565 |
| 0.240236046 | -1.664105387 | 0.096091371 | 0.403478565 |
| 0.076810725 | 1.663957074 | 0.096121008 | 0.403561333 |
| 0.48042351 | -1.663756214 | 0.096161157 | 0.403688212 |
| 0.197984736 | -1.663680558 | 0.096176284 | 0.403710028 |
| 1.388514424 | -1.663453022 | 0.096221787 | 0.403859339 |
| 0.417072627 | 1.663347512 | 0.096242893 | 0.40390623 |
| 0.326237225 | 1.663280851 | 0.09625623 | 0.403920507 |
| 0.111145375 | -1.663145809 | 0.096283252 | 0.403992205 |
| 0.154688398 | -1.662968581 | 0.096318725 | 0.404099342 |
| 0.809573327 | -1.662671877 | 0.096378135 | 0.404306871 |
| 0.141261952 | -1.662405534 | 0.09643149 | 0.404454268 |
| 0.109360712 | 1.662397169 | 0.096433166 | 0.404454268 |
| 0.957429527 | 1.662283073 | 0.09645603 | 0.404508435 |
| 0.456656096 | 1.662165784 | 0.096479538 | 0.404565292 |
| 0.887166141 | 1.662076446 | 0.096497448 | 0.404578481 |
| 0.777459961 | -1.66205082 | 0.096502585 | 0.404578481 |
| 0.147178463 | -1.661810246 | 0.096550827 | 0.404738997 |
| 0.100739651 | 1.661713433 | 0.096570246 | 0.404778668 |
| 0.501486775 | 1.661569311 | 0.096599161 | 0.404858126 |
| 0.109335504 | -1.661326879 | 0.096647814 | 0.405020289 |
| 0.309552203 | -1.661229879 | 0.096667287 | 0.405038741 |
| 0.794845484 | 1.661198136 | 0.09667366 | 0.405038741 |
| 0.415250208 | -1.66115608 | 0.096682104 | 0.405038741 |
| 0.376488236 | 1.661023216 | 0.096708784 | 0.405108772 |
| 0.459000052 | -1.660950501 | 0.096723388 | 0.405128209 |
| 0.989426153 | 1.660725465 | 0.096768597 | 0.405275814 |
| 0.258714724 | 1.66031087 | 0.09685193 | 0.405583044 |
| 0.339610001 | -1.659980246 | 0.096918427 | 0.40581971 |
| 0.216615471 | 1.659740909 | 0.096966586 | 0.40585628 |
| 0.286004337 | -1.659679911 | 0.096978863 | 0.40585628 |
| 0.5220575 | 1.659557746 | 0.097003455 | 0.40585628 |
| 1.409151824 | -1.659511708 | 0.097012723 | 0.40585628 |
| 0.354789152 | -1.659469526 | 0.097021217 | 0.40585628 |
| 0.269221285 | 1.659426242 | 0.097029932 | 0.40585628 |
| 0.197922338 | -1.659346445 | 0.097046001 | 0.40585628 |
| 0.493475492 | 1.65933049 | 0.097049214 | 0.40585628 |

| | | | |
|---|---|---|---|
| 0.234829299 | 1.659317396 | 0.097051852 | 0.40585628 |
| 0.460482383 | -1.65930967 | 0.097053408 | 0.40585628 |
| 0.349390439 | -1.659307295 | 0.097053886 | 0.40585628 |
| 0.288986147 | -1.659292593 | 0.097056847 | 0.40585628 |
| 0.76105428 | -1.659292187 | 0.097056929 | 0.40585628 |
| 0.343516649 | -1.659171552 | 0.097081228 | 0.405916143 |
| 0.243682407 | -1.659055117 | 0.097104686 | 0.405969328 |
| 0.097858091 | -1.658987786 | 0.097118253 | 0.405969328 |
| 0.591113271 | -1.65895975 | 0.097123903 | 0.405969328 |
| 0.403663557 | -1.658875647 | 0.097140853 | 0.405998437 |
| 0.137902923 | 1.658578964 | 0.097200664 | 0.406206658 |
| 1.540195668 | -1.658404357 | 0.097235878 | 0.406312058 |
| 0.679850977 | -1.658233786 | 0.097270288 | 0.406414075 |
| 0.299988476 | 1.65773089 | 0.097371796 | 0.406796392 |
| 0.079288918 | -1.657651335 | 0.097387862 | 0.406821708 |
| 0.348956419 | 1.657255968 | 0.097467735 | 0.40709036 |
| 0.132911613 | 1.657233883 | 0.097472199 | 0.40709036 |
| 0.578241167 | 1.656715713 | 0.097576965 | 0.407486055 |
| 1.370521816 | 1.656558416 | 0.097608786 | 0.407507445 |
| 0.083299539 | 1.656556526 | 0.097609168 | 0.407507445 |
| 0.218538454 | 1.656541761 | 0.097612155 | 0.407507445 |
| 0.157178803 | -1.656336489 | 0.097653695 | 0.407639007 |
| 0.326432745 | -1.656173195 | 0.09768675 | 0.407708767 |
| 0.13844064 | 1.656154859 | 0.097690462 | 0.407708767 |
| 0.286817028 | 1.65603061 | 0.09771562 | 0.407771906 |
| 0.295948194 | -1.655903527 | 0.097741357 | 0.407837449 |
| 0.376620689 | 1.655016735 | 0.097921103 | 0.408541851 |
| 0.257331216 | 1.654853624 | 0.097954193 | 0.408541851 |
| 0.659099641 | 1.654823816 | 0.097960242 | 0.408541851 |
| 0.157927989 | 1.654823651 | 0.097960275 | 0.408541851 |
| 1.934306348 | 1.654822967 | 0.097960414 | 0.408541851 |
| 0.144086989 | -1.654664218 | 0.097992629 | 0.408616297 |
| 0.878830867 | -1.654635959 | 0.097998365 | 0.408616297 |
| 0.16784221 | -1.65445182 | 0.098035745 | 0.408730242 |
| 0.436074472 | 1.654326154 | 0.098061262 | 0.408794707 |
| 0.10550768 | -1.654202618 | 0.098086351 | 0.408843515 |
| 0.146706628 | -1.654155465 | 0.098095929 | 0.408843515 |
| 0.351267085 | -1.654119982 | 0.098103137 | 0.408843515 |
| 0.144893933 | -1.654046747 | 0.098118015 | 0.408863611 |
| 0.226837056 | 1.653895973 | 0.098148651 | 0.40894936 |
| 0.462341011 | -1.653815101 | 0.098165087 | 0.40897593 |
| 0.287315212 | -1.653643583 | 0.098199952 | 0.409079267 |
| 0.361916311 | 1.653318823 | 0.098265994 | 0.409263422 |
| 0.198882365 | -1.653313195 | 0.098267139 | 0.409263422 |
| 0.119060401 | -1.653277713 | 0.098274357 | 0.409263422 |

| | | | |
|---|---|---|---|
| 2.002818122 | 1.65319089 | 0.09829202 | 0.409295058 |
| 0.334337957 | -1.653130401 | 0.098304327 | 0.409304387 |
| 0.633952353 | -1.653074613 | 0.098315679 | 0.409309737 |
| 0.201400375 | -1.652972425 | 0.098336476 | 0.409354401 |
| 0.098666726 | -1.65291401 | 0.098348365 | 0.409361982 |
| 1.424265162 | -1.652789647 | 0.098373682 | 0.409392643 |
| 0.390295739 | -1.652778899 | 0.09837587 | 0.409392643 |
| 0.3861038 | 1.652658508 | 0.098400383 | 0.409422131 |
| 0.233982277 | 1.652645188 | 0.098403096 | 0.409422131 |
| 1.098578908 | 1.652468352 | 0.098439112 | 0.409499358 |
| 0.433029833 | -1.652422568 | 0.098448438 | 0.409499358 |
| 0.325922704 | -1.65240571 | 0.098451872 | 0.409499358 |
| 1.106730215 | -1.652216816 | 0.09849036 | 0.40957743 |
| 0.044833709 | 1.652202096 | 0.098493359 | 0.40957743 |
| 0.570775826 | -1.652165273 | 0.098500864 | 0.40957743 |
| 0.203283747 | 1.652094146 | 0.09851536 | 0.409595819 |
| 2.347699115 | 1.651563314 | 0.098623604 | 0.410003935 |
| 0.343193636 | -1.651203297 | 0.09869707 | 0.410222694 |
| 0.11252785 | 1.651135502 | 0.09871091 | 0.410222694 |
| 0.941551668 | -1.651005029 | 0.098737548 | 0.410222694 |
| 0.257463186 | -1.650974693 | 0.098743743 | 0.410222694 |
| 0.664811202 | 1.650972644 | 0.098744161 | 0.410222694 |
| 0.455710659 | -1.650947524 | 0.098749291 | 0.410222694 |
| 0.352647152 | -1.650938612 | 0.098751111 | 0.410222694 |
| 1.036181843 | -1.650910059 | 0.098756942 | 0.410222694 |
| 0.066464959 | -1.650439137 | 0.098853152 | 0.410580392 |
| 0.231803175 | 1.650383651 | 0.098864493 | 0.410585552 |
| 0.307533201 | 1.650229247 | 0.098896057 | 0.410670501 |
| 0.143555005 | -1.650159788 | 0.098910259 | 0.410670501 |
| 0.541075344 | 1.650135382 | 0.09891525 | 0.410670501 |
| 0.136626873 | 1.650031056 | 0.098936584 | 0.410717137 |
| 0.525623418 | 1.6499322 | 0.098956804 | 0.410721866 |
| 1.515525838 | 1.64992671 | 0.098957927 | 0.410721866 |
| 0.548761191 | -1.649786097 | 0.098986693 | 0.410799324 |
| 0.105389424 | 1.649707686 | 0.099002737 | 0.410823974 |
| 0.362548569 | 1.649613184 | 0.099022077 | 0.410862291 |
| 0.263375579 | 1.649459557 | 0.099053522 | 0.41091136 |
| 2.316877803 | -1.649409959 | 0.099063676 | 0.41091136 |
| 0.757139506 | -1.649401452 | 0.099065417 | 0.41091136 |
| 0.340367393 | -1.649319504 | 0.099082196 | 0.41091136 |
| 1.914332007 | 1.649268849 | 0.099092569 | 0.41091136 |
| 0.953631127 | -1.649259212 | 0.099094542 | 0.41091136 |
| 0.532636759 | 1.649187506 | 0.099109227 | 0.410930342 |
| 1.011828462 | 1.649067076 | 0.099133894 | 0.410990706 |
| 0.682046327 | 1.649004109 | 0.099146793 | 0.411002274 |

| | | | |
|---|---|---|---|
| 0.28670778 | 1.648934647 | 0.099161024 | 0.411007307 |
| 0.479416986 | -1.648899504 | 0.099168225 | 0.411007307 |
| 0.409397007 | 1.648848992 | 0.099178575 | 0.411008308 |
| 0.227536676 | -1.648583512 | 0.099232989 | 0.411191894 |
| 0.097607136 | 1.648165772 | 0.099318659 | 0.411504945 |
| 0.595492947 | -1.64807433 | 0.099337419 | 0.411540737 |
| 0.345338734 | -1.647396152 | 0.099476646 | 0.412015849 |
| 0.411184177 | -1.647351284 | 0.099485862 | 0.412015849 |
| 0.097398687 | -1.647324613 | 0.099491341 | 0.412015849 |
| 0.595079282 | 1.64731831 | 0.099492636 | 0.412015849 |
| 1.903164435 | 1.647018781 | 0.099554186 | 0.412228748 |
| 0.168593514 | -1.646944817 | 0.099569389 | 0.412249716 |
| 0.280857495 | 1.646602951 | 0.099639683 | 0.412498753 |
| 0.153699082 | -1.64647297 | 0.099666421 | 0.412567433 |
| 0.209129918 | 1.646167392 | 0.099729301 | 0.412752188 |
| 0.357227563 | 1.646157403 | 0.099731357 | 0.412752188 |
| 1.915839832 | 1.645915035 | 0.099781253 | 0.41291666 |
| 0.739447773 | -1.645701775 | 0.099825173 | 0.413056371 |
| 0.421419848 | 1.64538143 | 0.099891177 | 0.413287419 |
| 0.529802594 | -1.645157884 | 0.099937256 | 0.413404505 |
| 1.537241464 | -1.645103209 | 0.099948529 | 0.413404505 |
| 0.836441268 | 1.645096172 | 0.09994998 | 0.413404505 |
| 1.161217406 | -1.644713837 | 0.100028838 | 0.413638922 |
| 0.583573201 | -1.644704238 | 0.100030818 | 0.413638922 |
| 0.191030998 | -1.644673423 | 0.100037176 | 0.413638922 |
| 0.353003554 | 1.644596579 | 0.100053033 | 0.413662417 |
| 0.171573862 | -1.644380352 | 0.100097661 | 0.41380485 |
| 0.100109829 | -1.644181048 | 0.10013881 | 0.413932875 |
| 0.356909896 | -1.644103446 | 0.100154836 | 0.413957033 |
| 0.60859337 | -1.643996526 | 0.10017692 | 0.413999923 |
| 1.417090823 | -1.643954611 | 0.100185578 | 0.413999923 |
| 0.178167184 | -1.643750725 | 0.100227703 | 0.414131907 |
| 0.618887288 | 1.643667032 | 0.100244999 | 0.414144017 |
| 0.536245711 | -1.643637968 | 0.100251006 | 0.414144017 |
| 0.339728283 | -1.643511542 | 0.100277139 | 0.414209888 |
| 0.49374903 | 1.643172617 | 0.100347224 | 0.414398988 |
| 0.919291448 | -1.643148896 | 0.10035213 | 0.414398988 |
| 1.158450523 | -1.643140809 | 0.100353803 | 0.414398988 |
| 1.015014778 | -1.643093023 | 0.100363688 | 0.414398988 |
| 0.134584779 | 1.64303252 | 0.100376205 | 0.414408585 |
| 0.492046938 | -1.642801736 | 0.100423961 | 0.414543676 |
| 0.275850468 | -1.642727127 | 0.100439404 | 0.414543676 |
| 0.426574421 | -1.642726594 | 0.100439514 | 0.414543676 |
| 0.106029361 | 1.642645077 | 0.100456388 | 0.414571238 |
| 0.379592104 | 1.642554642 | 0.100475112 | 0.414606425 |

| | | | |
|---|---|---|---|
| 0.289710027 | -1.642448568 | 0.100497077 | 0.414654977 |
| 3.030226363 | -1.642378033 | 0.100511685 | 0.414673168 |
| 0.291250051 | -1.642080823 | 0.100573255 | 0.414885087 |
| 0.1386671 | 1.641956925 | 0.100598931 | 0.414948904 |
| 0.294697033 | -1.641730789 | 0.100645808 | 0.415100148 |
| 0.961971415 | 1.64164185 | 0.100664249 | 0.415134095 |
| 0.232949406 | 1.641509439 | 0.100691709 | 0.415205225 |
| 0.471742285 | -1.641411505 | 0.100712023 | 0.415222123 |
| 0.535532472 | 1.641383948 | 0.10071774 | 0.415222123 |
| 0.218943334 | 1.641341988 | 0.100726445 | 0.415222123 |
| 0.112012692 | 1.641060948 | 0.100784764 | 0.415420411 |
| 0.111687298 | 1.64085505 | 0.100827508 | 0.415554466 |
| 0.239245176 | 1.640711435 | 0.10085733 | 0.415604037 |
| 0.309557775 | 1.640698679 | 0.100859979 | 0.415604037 |
| 0.119608381 | -1.640575734 | 0.100885516 | 0.415646835 |
| 0.135823623 | 1.64055024 | 0.100890811 | 0.415646835 |
| 0.239220039 | -1.640495405 | 0.100902203 | 0.415651649 |
| 0.311093998 | -1.640359492 | 0.100930443 | 0.415725857 |
| 1.922586999 | 1.640292442 | 0.100944376 | 0.415741132 |
| 0.141534146 | 1.639944198 | 0.10101677 | 0.415997147 |
| 0.181844108 | 1.639876295 | 0.10103089 | 0.4160013 |
| 0.885083606 | 1.639812717 | 0.101044113 | 0.4160013 |
| 1.211524645 | 1.639791753 | 0.101048474 | 0.4160013 |
| 0.117985183 | -1.639675274 | 0.101072703 | 0.416032624 |
| 0.502469635 | -1.639611857 | 0.101085896 | 0.416032624 |
| 0.347778578 | -1.63960761 | 0.10108678 | 0.416032624 |
| 0.692794226 | -1.639479776 | 0.101113379 | 0.416099977 |
| 0.382857204 | 1.639324763 | 0.101145641 | 0.416153659 |
| 0.523364271 | -1.639277997 | 0.101155376 | 0.416153659 |
| 0.724556732 | 1.63926957 | 0.101157131 | 0.416153659 |
| 0.49436425 | -1.639220046 | 0.10116744 | 0.416153965 |
| 0.135645118 | 1.639095492 | 0.101193374 | 0.416218532 |
| 0.483453277 | 1.638995709 | 0.101214153 | 0.416261891 |
| 0.688699543 | -1.638914589 | 0.101231049 | 0.416289268 |
| 0.237798701 | -1.638721765 | 0.101271219 | 0.416412341 |
| 0.502977232 | 1.638626633 | 0.101291042 | 0.416451733 |
| 0.330288011 | -1.638546055 | 0.101307835 | 0.416478661 |
| 0.472146108 | -1.638193448 | 0.101381346 | 0.416701117 |
| 0.140945332 | -1.638188178 | 0.101382445 | 0.416701117 |
| 0.147958748 | -1.637416368 | 0.1015435 | 0.417278883 |
| 0.119093852 | 1.637381818 | 0.101550715 | 0.417278883 |
| 0.139877705 | -1.637367026 | 0.101553804 | 0.417278883 |
| 0.090842512 | -1.637297384 | 0.101568347 | 0.41729647 |
| 0.133189755 | 1.637025552 | 0.101625131 | 0.417487578 |
| 1.024149669 | -1.636682955 | 0.101696732 | 0.417739517 |

| | | | |
|---|---|---|---|
| 0.227346037 | 1.636579303 | 0.101718403 | 0.417786325 |
| 0.300146007 | -1.636243586 | 0.101788618 | 0.418032487 |
| 1.057919263 | 1.636084231 | 0.10182196 | 0.418127184 |
| 1.356905468 | 1.635408874 | 0.101963363 | 0.418665565 |
| 0.463027995 | -1.635209796 | 0.102005075 | 0.418794542 |
| 0.264467713 | -1.635039281 | 0.102040813 | 0.418898969 |
| 0.107950509 | -1.634970162 | 0.102055303 | 0.418916153 |
| 0.067450933 | -1.634818866 | 0.102087025 | 0.418946933 |
| 1.047293521 | 1.634786967 | 0.102093714 | 0.418946933 |
| 1.047293521 | 1.634786967 | 0.102093714 | 0.418946933 |
| 0.26187247 | 1.634646303 | 0.102123215 | 0.418947843 |
| 0.149470715 | 1.634644623 | 0.102123568 | 0.418947843 |
| 0.452617576 | -1.634638517 | 0.102124848 | 0.418947843 |
| 0.242604602 | -1.634504819 | 0.102152895 | 0.419020623 |
| 0.081297602 | -1.634388167 | 0.102177371 | 0.419078741 |
| 2.342387652 | 1.634305417 | 0.102194737 | 0.419107687 |
| 0.167693283 | -1.634139597 | 0.102229542 | 0.419178197 |
| 0.580533618 | 1.634125271 | 0.10223255 | 0.419178197 |
| 0.508308129 | 1.634075885 | 0.102242918 | 0.419178436 |
| 0.245684843 | 1.634025656 | 0.102253464 | 0.419179403 |
| 0.8389746 | 1.63348615 | 0.102366791 | 0.419601674 |
| 0.101873828 | -1.633348748 | 0.10239567 | 0.419677735 |
| 1.071579439 | 1.633266502 | 0.102412959 | 0.419706287 |
| 0.114749354 | 1.632676347 | 0.102537085 | 0.420172625 |
| 0.375843486 | -1.632362186 | 0.10260321 | 0.420401221 |
| 0.144508782 | -1.632234804 | 0.102630032 | 0.420468745 |
| 0.410882625 | 1.632053444 | 0.102668228 | 0.420582853 |
| 0.622492849 | -1.631961454 | 0.102687607 | 0.420587845 |
| 0.296705 | -1.631949449 | 0.102690136 | 0.420587845 |
| 0.454070443 | 1.631586873 | 0.102766545 | 0.420858401 |
| 0.933615777 | -1.631387388 | 0.102808604 | 0.42098824 |
| 0.289667255 | -1.631085272 | 0.102872328 | 0.421206758 |
| 2.028800136 | -1.630982066 | 0.102894104 | 0.421253496 |
| 0.561760695 | -1.630919494 | 0.102907308 | 0.421265135 |
| 0.165032146 | 1.63084122 | 0.102923827 | 0.421267865 |
| 1.79432837 | -1.630818147 | 0.102928697 | 0.421267865 |
| 1.832711709 | 1.630726379 | 0.102948068 | 0.421276743 |
| 0.20341718 | 1.630685722 | 0.102956651 | 0.421276743 |
| 0.211664649 | 1.630660618 | 0.102961951 | 0.421276743 |
| 0.366525858 | -1.630491888 | 0.102997578 | 0.42138011 |
| 0.198198918 | -1.630368958 | 0.103023541 | 0.421443922 |
| 0.113524008 | 1.630034379 | 0.103094231 | 0.421666352 |
| 0.44858879 | 1.630013436 | 0.103098657 | 0.421666352 |
| 0.110429963 | 1.629865449 | 0.103129937 | 0.42175186 |
| 0.436100996 | 1.629798352 | 0.103144122 | 0.421767446 |

| | | | |
|---|---|---|---|
| 0.754995845 | -1.629365011 | 0.103235771 | 0.422068042 |
| 0.399838439 | -1.629352608 | 0.103238395 | 0.422068042 |
| 0.487730379 | -1.629093181 | 0.103293295 | 0.422250027 |
| 0.105308274 | 1.628374437 | 0.103445515 | 0.422673245 |
| 0.659157234 | -1.628358916 | 0.103448804 | 0.422673245 |
| 0.659157234 | -1.628358916 | 0.103448804 | 0.422673245 |
| 0.659157234 | -1.628358916 | 0.103448804 | 0.422673245 |
| 0.659157234 | -1.628358916 | 0.103448804 | 0.422673245 |
| 0.128571847 | -1.628184051 | 0.103485866 | 0.422782187 |
| 0.243691583 | 1.628108212 | 0.103501943 | 0.422805384 |
| 0.212024098 | 1.627834981 | 0.103559881 | 0.422999562 |
| 0.130186553 | 1.627698438 | 0.103588845 | 0.423075363 |
| 0.16878326 | -1.627534118 | 0.103623709 | 0.423175245 |
| 0.199726477 | -1.62723162 | 0.103687914 | 0.423387068 |
| 0.327839905 | -1.627191631 | 0.103696405 | 0.423387068 |
| 0.264261723 | -1.627063379 | 0.103723638 | 0.423434896 |
| 0.292702555 | -1.627038374 | 0.103728948 | 0.423434896 |
| 1.140463327 | -1.626840247 | 0.103771031 | 0.423564159 |
| 0.316974536 | 1.626612623 | 0.103819397 | 0.423719036 |
| 0.617589536 | 1.626228794 | 0.103900993 | 0.424009493 |
| 0.164095858 | 1.626179619 | 0.103911451 | 0.42400961 |
| 0.182075385 | -1.6259336 | 0.103963781 | 0.424180574 |
| 1.000206664 | -1.62573256 | 0.10400656 | 0.424294079 |
| 0.185224489 | -1.625704784 | 0.104012472 | 0.424294079 |
| 0.240908222 | 1.625610616 | 0.104032515 | 0.424310932 |
| 0.774635371 | 1.625587315 | 0.104037476 | 0.424310932 |
| 0.413764451 | -1.625301893 | 0.104098248 | 0.424492871 |
| 0.185143309 | -1.625279738 | 0.104102967 | 0.424492871 |
| 1.572584882 | -1.624982785 | 0.104166227 | 0.424708229 |
| 0.366265892 | -1.624751348 | 0.104215551 | 0.424816996 |
| 0.152833224 | -1.624691667 | 0.104228274 | 0.424816996 |
| 0.312654301 | -1.624675989 | 0.104231616 | 0.424816996 |
| 0.540970113 | 1.624627671 | 0.104241917 | 0.424816996 |
| 0.451876851 | -1.624594099 | 0.104249075 | 0.424816996 |
| 0.096516557 | 1.624563521 | 0.104255595 | 0.424816996 |
| 0.273595459 | 1.624483295 | 0.104272703 | 0.424844128 |
| 0.778754072 | -1.624338388 | 0.104303609 | 0.424927467 |
| 0.709014977 | 1.624233166 | 0.104326055 | 0.424942698 |
| 0.173084101 | 1.624222875 | 0.10432825 | 0.424942698 |
| 0.134265208 | -1.624104413 | 0.104353526 | 0.425002178 |
| 0.28210923 | 1.624056458 | 0.10436376 | 0.425002178 |
| 0.750929455 | 1.623984833 | 0.104379046 | 0.425021856 |
| 0.123222701 | -1.623878431 | 0.104401757 | 0.425071763 |
| 0.118201364 | -1.62368643 | 0.104442749 | 0.425196082 |
| 0.999211745 | -1.623581654 | 0.104465123 | 0.425244593 |

| | | | |
|---|---|---|---|
| 0.423764923 | -1.623484497 | 0.104485875 | 0.425286485 |
| 0.178613868 | 1.623057435 | 0.104577128 | 0.425586307 |
| 0.522782341 | 1.623041793 | 0.104580471 | 0.425586307 |
| 0.361611118 | -1.622987723 | 0.104592029 | 0.425590746 |
| 0.433556664 | -1.622890809 | 0.104612749 | 0.425632456 |
| 0.183544156 | 1.622836016 | 0.104624464 | 0.42563753 |
| 0.396767834 | -1.622621809 | 0.104670276 | 0.425781297 |
| 0.599123904 | 1.62246306 | 0.104704236 | 0.425876835 |
| 0.194517081 | 1.622108185 | 0.104780186 | 0.426143123 |
| 0.492035615 | -1.621801406 | 0.104845877 | 0.426345643 |
| 0.121395839 | 1.621777704 | 0.104850954 | 0.426345643 |
| 0.996546646 | -1.621407704 | 0.10493023 | 0.426625327 |
| 0.132253559 | -1.621291257 | 0.104955189 | 0.426679088 |
| 0.09188768 | 1.621248099 | 0.104964441 | 0.426679088 |
| 1.34495762 | -1.620977367 | 0.105022493 | 0.426872389 |
| 0.358360869 | -1.620861211 | 0.105047407 | 0.426930976 |
| 0.327584037 | -1.620766205 | 0.105067789 | 0.426945019 |
| 0.374209668 | 1.620703254 | 0.105081296 | 0.426945019 |
| 0.31760518 | 1.620698268 | 0.105082365 | 0.426945019 |
| 0.299899794 | -1.620591328 | 0.105105313 | 0.426995586 |
| 0.089351778 | 1.620395176 | 0.105147415 | 0.427112645 |
| 0.075380518 | -1.620355596 | 0.105155913 | 0.427112645 |
| 0.074417935 | 1.620310277 | 0.105165642 | 0.427112645 |
| 1.485121705 | 1.620024595 | 0.105226994 | 0.427276525 |
| 0.2865859 | -1.620024511 | 0.105227012 | 0.427276525 |
| 0.509979582 | -1.619921677 | 0.105249103 | 0.427307412 |
| 0.496395272 | -1.619891259 | 0.105255638 | 0.427307412 |
| 0.337258378 | -1.619649598 | 0.105307569 | 0.427475553 |
| 0.489747273 | -1.619486165 | 0.105342701 | 0.427575475 |
| 0.578097316 | -1.619432491 | 0.105354241 | 0.427579629 |
| 0.546934418 | -1.619371428 | 0.105367371 | 0.427585576 |
| 0.238848675 | 1.619267052 | 0.105389816 | 0.427585576 |
| 0.669705367 | -1.619259244 | 0.105391496 | 0.427585576 |
| 0.37989074 | -1.619230059 | 0.105397773 | 0.427585576 |
| 0.134140081 | 1.619109029 | 0.105423806 | 0.42764852 |
| 0.193652923 | 1.618811324 | 0.105487865 | 0.427865683 |
| 0.112192504 | -1.618609535 | 0.105531302 | 0.427964447 |
| 0.204672696 | -1.618600412 | 0.105533266 | 0.427964447 |
| 0.223010819 | 1.618526444 | 0.105549193 | 0.427986344 |
| 0.229627128 | 1.618454307 | 0.105564726 | 0.428006646 |
| 0.127801271 | -1.618324129 | 0.105592763 | 0.428072179 |
| 0.331935442 | -1.618281495 | 0.105601947 | 0.428072179 |
| 0.697453409 | -1.618188849 | 0.105621905 | 0.428100454 |
| 1.523634709 | -1.618151367 | 0.105629981 | 0.428100454 |
| 0.303962719 | -1.618085115 | 0.105644256 | 0.428115634 |

| | | | |
|---|---|---|---|
| 0.811078777 | -1.617990076 | 0.105664736 | 0.428125355 |
| 0.356823117 | -1.617962931 | 0.105670587 | 0.428125355 |
| 0.446619206 | 1.6179274 | 0.105678244 | 0.428125355 |
| 0.109402032 | 1.617747654 | 0.105716992 | 0.428239658 |
| 2.107997502 | -1.617619053 | 0.105744721 | 0.428309309 |
| 0.246642051 | 1.617014998 | 0.105875044 | 0.428794454 |
| 0.166971726 | 1.616947837 | 0.105889541 | 0.428810455 |
| 0.149194743 | -1.616828243 | 0.105915361 | 0.42885692 |
| 0.290731354 | 1.616796982 | 0.105922111 | 0.42885692 |
| 0.119824687 | 1.616282792 | 0.106033186 | 0.42923869 |
| 0.259545645 | 1.616232019 | 0.106044158 | 0.42923869 |
| 0.339549433 | 1.616206728 | 0.106049625 | 0.42923869 |
| 0.097355631 | -1.616165053 | 0.106058632 | 0.42923869 |
| 0.111680867 | -1.616052105 | 0.106083048 | 0.429294772 |
| 1.98472716 | -1.615479159 | 0.10620697 | 0.429753482 |
| 0.655034317 | -1.615353579 | 0.106234147 | 0.429820673 |
| 0.411758687 | -1.614675076 | 0.106381078 | 0.43034076 |
| 0.168382608 | -1.614662235 | 0.10638386 | 0.43034076 |
| 0.514363074 | 1.614526084 | 0.106413364 | 0.430417285 |
| 0.066151047 | -1.614460281 | 0.106427625 | 0.430432149 |
| 0.062237141 | -1.61439345 | 0.106442112 | 0.430447919 |
| 0.628348952 | 1.614305858 | 0.1064611 | 0.43048189 |
| 1.040284356 | 1.6141012 | 0.106505477 | 0.430575687 |
| 1.040284356 | 1.6141012 | 0.106505477 | 0.430575687 |
| 0.094797738 | -1.61396286 | 0.106535483 | 0.430615366 |
| 0.357444865 | -1.613945973 | 0.106539146 | 0.430615366 |
| 0.435002993 | 1.613889497 | 0.106551397 | 0.430615366 |
| 0.231184551 | -1.613860646 | 0.106557657 | 0.430615366 |
| 0.180118955 | -1.613764608 | 0.106578494 | 0.430656769 |
| 0.195734047 | -1.613098016 | 0.106723215 | 0.431198695 |
| 0.486783685 | -1.6129907 | 0.106746528 | 0.431250035 |
| 0.501462711 | -1.612764241 | 0.106795738 | 0.431399819 |
| 0.250830332 | 1.612722431 | 0.106804825 | 0.431399819 |
| 0.692484622 | -1.612580727 | 0.106835628 | 0.431481373 |
| 0.354427229 | -1.612425624 | 0.106869353 | 0.431574706 |
| 0.108200845 | -1.612291956 | 0.106898423 | 0.431578772 |
| 1.431460541 | 1.612289248 | 0.106899012 | 0.431578772 |
| 0.983007009 | 1.612274572 | 0.106902204 | 0.431578772 |
| 1.438621504 | -1.612088631 | 0.106942654 | 0.431668567 |
| 0.205760984 | -1.612074723 | 0.10694568 | 0.431668567 |
| 1.211991636 | -1.612024252 | 0.106956662 | 0.43167004 |
| 1.556697177 | -1.611810361 | 0.107003213 | 0.43181505 |
| 0.443086444 | 1.611643386 | 0.107039564 | 0.431918875 |
| 0.19560259 | -1.611152383 | 0.107146513 | 0.432280145 |
| 0.295269092 | 1.611074515 | 0.107163482 | 0.432280145 |

| | | | |
|---|---|---|---|
| 0.219126359 | -1.61106691 | 0.10716514 | 0.432280145 |
| 0.96463267 | 1.611012028 | 0.107177101 | 0.432280145 |
| 1.850286893 | -1.610988379 | 0.107182255 | 0.432280145 |
| 0.698108634 | -1.610896406 | 0.107202304 | 0.432290825 |
| 1.430303796 | 1.610864812 | 0.107209191 | 0.432290825 |
| 0.333859438 | -1.610788477 | 0.107225833 | 0.432290825 |
| 0.349966124 | 1.610781141 | 0.107227433 | 0.432290825 |
| 0.192041304 | 1.61069213 | 0.107246842 | 0.432293104 |
| 0.057876042 | 1.610681027 | 0.107249263 | 0.432293104 |
| 0.139941841 | -1.610515223 | 0.107285425 | 0.432395996 |
| 1.432855318 | 1.610355602 | 0.107320247 | 0.43249347 |
| 0.271762995 | 1.610285424 | 0.10733556 | 0.432512308 |
| 0.310121218 | -1.610150843 | 0.10736493 | 0.432587783 |
| 0.554649414 | 1.610047523 | 0.107387482 | 0.432631931 |
| 0.4311644 | 1.610003151 | 0.107397168 | 0.432631931 |
| 1.881528803 | -1.609903271 | 0.107418975 | 0.432640631 |
| 0.150453182 | -1.609895781 | 0.10742061 | 0.432640631 |
| 1.434109551 | 1.609804368 | 0.107440571 | 0.432678164 |
| 0.183583216 | -1.609584349 | 0.107488627 | 0.432828821 |
| 0.456789374 | 1.609517813 | 0.107503163 | 0.432844485 |
| 0.08164654 | 1.609399617 | 0.107528989 | 0.432902039 |
| 0.53683188 | -1.609341165 | 0.107541763 | 0.432902039 |
| 0.610687889 | -1.60930622 | 0.1075494 | 0.432902039 |
| 0.188968463 | -1.609178977 | 0.107577212 | 0.432971122 |
| 0.631382991 | 1.608775765 | 0.107665382 | 0.433283095 |
| 1.020484003 | -1.608607722 | 0.107702145 | 0.433387431 |
| 0.385411549 | -1.608532757 | 0.107718548 | 0.433387431 |
| 0.148394173 | -1.608500693 | 0.107725565 | 0.433387431 |
| 0.073688489 | -1.608462395 | 0.107733946 | 0.433387431 |
| 0.249004761 | -1.608263308 | 0.107777523 | 0.433477196 |
| 0.987874264 | -1.608227635 | 0.107785333 | 0.433477196 |
| 0.433590176 | -1.608214335 | 0.107788245 | 0.433477196 |
| 0.099118657 | 1.607895407 | 0.107858088 | 0.433698139 |
| 0.197837073 | 1.607866053 | 0.107864518 | 0.433698139 |
| 0.455545778 | 1.607748239 | 0.107890329 | 0.433759022 |
| 0.243633165 | -1.607605262 | 0.107921659 | 0.433842082 |
| 0.456376817 | 1.607455458 | 0.107954493 | 0.433931169 |
| 0.642938754 | -1.607345573 | 0.107978582 | 0.433985093 |
| 0.089890265 | -1.607131666 | 0.108025488 | 0.43401028 |
| 1.326203389 | 1.607130715 | 0.108025697 | 0.43401028 |
| 0.203019784 | -1.607126992 | 0.108026513 | 0.43401028 |
| 0.972135895 | -1.6070902 | 0.108034583 | 0.43401028 |
| 0.214575631 | -1.607073606 | 0.108038222 | 0.43401028 |
| 0.345600931 | 1.606971701 | 0.108060576 | 0.434057192 |
| 0.159759404 | -1.606855404 | 0.108086091 | 0.434116793 |

| | | | |
|---|---|---|---|
| 0.303976582 | -1.606756356 | 0.108107826 | 0.434161199 |
| 0.104681926 | 1.606598986 | 0.108142365 | 0.434257015 |
| 0.244955564 | -1.60642126 | 0.108181383 | 0.434370794 |
| 0.699038883 | -1.606175288 | 0.108235401 | 0.434544777 |
| 0.509917167 | 1.605894841 | 0.108297017 | 0.434746922 |
| 0.242376326 | 1.605848793 | 0.108307137 | 0.434746922 |
| 0.162958311 | -1.605593549 | 0.108363244 | 0.434929197 |
| 0.318425471 | -1.605348411 | 0.108417151 | 0.435102608 |
| 0.161513372 | -1.605210582 | 0.108447469 | 0.435181328 |
| 1.126962846 | -1.604914977 | 0.108512517 | 0.435376989 |
| 0.144999252 | -1.604812791 | 0.10853501 | 0.435376989 |
| 0.189105973 | -1.604803247 | 0.108537111 | 0.435376989 |
| 0.268832216 | 1.604794387 | 0.108539062 | 0.435376989 |
| 0.26358299 | 1.604665994 | 0.108567329 | 0.435447418 |
| 0.24947156 | -1.604526564 | 0.108598034 | 0.435527605 |
| 0.347293604 | -1.604339329 | 0.108639277 | 0.435650035 |
| 0.348246691 | -1.603777065 | 0.108763202 | 0.436093133 |
| 0.25217847 | -1.603740681 | 0.108771225 | 0.436093133 |
| 1.040906953 | -1.603663962 | 0.108788144 | 0.436117959 |
| 0.204208208 | -1.603379128 | 0.108850976 | 0.436326825 |
| 0.360842206 | 1.603288203 | 0.10887104 | 0.436364229 |
| 0.167764239 | -1.603028199 | 0.108928429 | 0.436551212 |
| 0.427297948 | 1.60263589 | 0.109015065 | 0.436855364 |
| 0.359611268 | -1.602174713 | 0.10911698 | 0.437094027 |
| 0.211615566 | -1.602127741 | 0.109127365 | 0.437094027 |
| 0.149500614 | 1.602125192 | 0.109127928 | 0.437094027 |
| 1.054466364 | 1.602092319 | 0.109135196 | 0.437094027 |
| 0.67117369 | -1.602091484 | 0.109135381 | 0.437094027 |
| 0.124294313 | -1.602074548 | 0.109139126 | 0.437094027 |
| 0.683338098 | -1.602021697 | 0.109150812 | 0.437097774 |
| 0.117655854 | -1.601845713 | 0.109189732 | 0.437210568 |
| 0.13225683 | 1.601675102 | 0.109227474 | 0.437318624 |
| 0.298728376 | -1.601453544 | 0.109276502 | 0.43747184 |
| 1.171546946 | -1.60113545 | 0.109346922 | 0.437710658 |
| 0.471973257 | 1.600882849 | 0.109402869 | 0.437891499 |
| 0.092142459 | -1.600633372 | 0.109458146 | 0.438069624 |
| 0.613525264 | -1.600486649 | 0.109490666 | 0.438156645 |
| 0.462933761 | 1.6003787 | 0.109514597 | 0.438209281 |
| 0.155644148 | -1.59992675 | 0.109614834 | 0.438567205 |
| 0.770305758 | 1.599574262 | 0.109693062 | 0.438837008 |
| 0.305137764 | -1.599479842 | 0.109714024 | 0.438877685 |
| 0.392442422 | 1.599146744 | 0.109788 | 0.439076809 |
| 0.537696997 | 1.599129223 | 0.109791893 | 0.439076809 |
| 0.279844255 | 1.599069202 | 0.109805227 | 0.439076809 |
| 0.585548594 | -1.599015248 | 0.109817215 | 0.439076809 |

| | | | |
|---|---|---|---|
| 0.18740429 | 1.599012617 | 0.109817799 | 0.439076809 |
| 0.14444806 | 1.598762891 | 0.109873298 | 0.439245566 |
| 0.28468759 | 1.598725479 | 0.109881614 | 0.439245566 |
| 0.386260627 | -1.598673693 | 0.109893126 | 0.439248399 |
| 0.17405472 | 1.598516022 | 0.109928183 | 0.43934533 |
| 0.201808855 | -1.598443947 | 0.109944211 | 0.439346761 |
| 0.237712093 | -1.598417232 | 0.109950152 | 0.439346761 |
| 0.49644065 | -1.598292599 | 0.109977874 | 0.439414347 |
| 0.55547229 | -1.59808027 | 0.110025114 | 0.439532563 |
| 0.306557337 | -1.598062437 | 0.110029082 | 0.439532563 |
| 0.591290995 | -1.597944407 | 0.11005535 | 0.439594304 |
| 0.678101903 | 1.59786511 | 0.110073 | 0.439621616 |
| 0.109943343 | -1.597753496 | 0.110097848 | 0.439677665 |
| 0.388860206 | 1.597639363 | 0.110123261 | 0.439735959 |
| 0.375590455 | -1.597538049 | 0.110145823 | 0.439782862 |
| 0.381991323 | -1.597434947 | 0.110168788 | 0.43983136 |
| 1.491037028 | 1.597165817 | 0.11022875 | 0.440027543 |
| 0.360746622 | -1.596913697 | 0.110284946 | 0.440136641 |
| 1.144059316 | 1.596906863 | 0.11028647 | 0.440136641 |
| 0.342375924 | -1.596897506 | 0.110288556 | 0.440136641 |
| 0.346361248 | -1.596782972 | 0.110314093 | 0.440195347 |
| 0.382547383 | 1.596635335 | 0.110347018 | 0.440282627 |
| 0.100909743 | -1.596587785 | 0.110357623 | 0.440282627 |
| 0.165587319 | -1.59620904 | 0.11044213 | 0.440576543 |
| 0.27784702 | -1.595896631 | 0.110511874 | 0.440811515 |
| 2.378948029 | -1.595711386 | 0.110553245 | 0.440933279 |
| 0.42716222 | 1.595633151 | 0.110570722 | 0.440959725 |
| 0.165497438 | 1.595550541 | 0.110589178 | 0.440990073 |
| 0.133364218 | 1.595292523 | 0.110646837 | 0.441176728 |
| 0.641167213 | -1.59512647 | 0.110683957 | 0.441251635 |
| 1.496210779 | -1.595111389 | 0.110687329 | 0.441251635 |
| 0.949275355 | 1.594800067 | 0.110756952 | 0.441485898 |
| 0.144653961 | -1.59466291 | 0.110787636 | 0.441564917 |
| 0.273665205 | -1.594390394 | 0.110848623 | 0.441742293 |
| 0.363690333 | -1.594366956 | 0.110853869 | 0.441742293 |
| 1.07020757 | -1.594242572 | 0.110881715 | 0.441809953 |
| 0.100503293 | 1.594183337 | 0.110894978 | 0.4418195 |
| 0.952198267 | -1.593887629 | 0.110961206 | 0.442040045 |
| 0.626722505 | 1.593782592 | 0.110984738 | 0.442067993 |
| 0.26105461 | 1.593735696 | 0.110995246 | 0.442067993 |
| 0.159770998 | -1.593710731 | 0.11100084 | 0.442067993 |
| 0.503635574 | -1.593462506 | 0.111056473 | 0.442221304 |
| 0.092678413 | 1.593441917 | 0.111061089 | 0.442221304 |
| 0.10603409 | 1.593377663 | 0.111075494 | 0.442235352 |
| 0.079368564 | -1.593323353 | 0.11108767 | 0.442240527 |

| | | | |
|---|---|---|---|
| 0.311819337 | -1.593271115 | 0.111099384 | 0.442243856 |
| 0.321411959 | 1.593194803 | 0.111116497 | 0.442268676 |
| 0.279853992 | -1.593111278 | 0.11113523 | 0.442299938 |
| 0.178750669 | -1.593026696 | 0.111154202 | 0.442332149 |
| 0.102342106 | -1.592855575 | 0.111192594 | 0.442366451 |
| 0.103612962 | 1.592813025 | 0.111202142 | 0.442366451 |
| 0.25159992 | -1.592800499 | 0.111204953 | 0.442366451 |
| 0.187664285 | 1.592794305 | 0.111206343 | 0.442366451 |
| 0.162938518 | -1.592354434 | 0.111305089 | 0.442715935 |
| 0.7183589 | -1.592185385 | 0.111343056 | 0.44282363 |
| 0.188177998 | 1.591946776 | 0.111396664 | 0.442938063 |
| 0.4526665 | -1.591945905 | 0.11139686 | 0.442938063 |
| 0.58741641 | 1.591911854 | 0.111404512 | 0.442938063 |
| 0.102814351 | 1.591857487 | 0.11141673 | 0.442943326 |
| 0.469570238 | -1.591742257 | 0.111442629 | 0.443002974 |
| 0.382445641 | 1.591637075 | 0.111466274 | 0.44305365 |
| 0.132991389 | -1.591457261 | 0.111506707 | 0.443171034 |
| 0.206603361 | -1.591039916 | 0.111600593 | 0.443500822 |
| 0.154157491 | -1.590712955 | 0.11167419 | 0.443740484 |
| 0.315152597 | -1.590662379 | 0.111685578 | 0.443740484 |
| 0.404659363 | -1.590626565 | 0.111693642 | 0.443740484 |
| 0.342258787 | -1.590503111 | 0.111721445 | 0.443807573 |
| 0.162447898 | 1.590378937 | 0.111749415 | 0.443875315 |
| 0.151531475 | -1.590231955 | 0.11178253 | 0.443943721 |
| 0.871922417 | -1.590205571 | 0.111788475 | 0.443943721 |
| 0.339938296 | -1.589190368 | 0.11201742 | 0.444726925 |
| 0.407242969 | 1.589166246 | 0.112022865 | 0.444726925 |
| 0.425978022 | -1.58912648 | 0.11203184 | 0.444726925 |
| 0.235131481 | -1.589115699 | 0.112034274 | 0.444726925 |
| 1.615282858 | -1.588991731 | 0.11206226 | 0.444726925 |
| 1.615282858 | -1.588991731 | 0.11206226 | 0.444726925 |
| 1.615282858 | -1.588991731 | 0.11206226 | 0.444726925 |
| 0.516882203 | -1.588885325 | 0.112086285 | 0.444778857 |
| 0.301537751 | -1.58877649 | 0.112110863 | 0.444832972 |
| 0.413907176 | -1.588704127 | 0.112127207 | 0.444854408 |
| 0.223417631 | -1.588532699 | 0.112165933 | 0.444964631 |
| 0.289338612 | -1.587746654 | 0.112343639 | 0.445587777 |
| 0.964005284 | -1.587740931 | 0.112344933 | 0.445587777 |
| 0.828006719 | 1.587548444 | 0.112388484 | 0.445706154 |
| 0.509241332 | -1.587512121 | 0.112396704 | 0.445706154 |
| 0.336662036 | -1.586807073 | 0.112556347 | 0.446256317 |
| 0.103919307 | 1.586802448 | 0.112557394 | 0.446256317 |
| 0.193718782 | -1.586751816 | 0.112568866 | 0.446258282 |
| 0.340522074 | -1.586527627 | 0.11261967 | 0.44641616 |
| 0.289805649 | 1.586308697 | 0.1126693 | 0.446569352 |

| | | | |
|---|---|---|---|
| 0.395146244 | -1.585806045 | 0.112783314 | 0.446963823 |
| 0.239203779 | -1.585754504 | 0.11279501 | 0.446963823 |
| 0.688970504 | 1.585724561 | 0.112801805 | 0.446963823 |
| 0.242075877 | 1.585615911 | 0.112826465 | 0.44701797 |
| 0.398381918 | -1.58538911 | 0.112877954 | 0.447166651 |
| 0.213590719 | 1.585311619 | 0.11289555 | 0.447166651 |
| 0.191407315 | -1.585305296 | 0.112896986 | 0.447166651 |
| 0.343559436 | -1.585126651 | 0.112937561 | 0.447283789 |
| 1.089201238 | 1.58504663 | 0.11295574 | 0.447312212 |
| 1.914342829 | -1.584943271 | 0.112979224 | 0.447361637 |
| 0.354903268 | -1.584675941 | 0.113039981 | 0.447558627 |
| 0.17610399 | 1.58456459 | 0.113065296 | 0.447615267 |
| 0.197284587 | -1.584467454 | 0.113087382 | 0.447659117 |
| 0.178977752 | -1.584246877 | 0.11313755 | 0.447814106 |
| 0.269731261 | 1.584176043 | 0.113153664 | 0.447834289 |
| 0.251034372 | 1.584093605 | 0.113172419 | 0.447864924 |
| 0.461184541 | 1.583872044 | 0.11322284 | 0.448020851 |
| 0.244588952 | -1.583779216 | 0.113243971 | 0.448049492 |
| 0.294318361 | -1.583743426 | 0.113252118 | 0.448049492 |
| 0.239188519 | -1.583651787 | 0.113272982 | 0.448088432 |
| 0.166052456 | -1.583394372 | 0.113331605 | 0.448269131 |
| 0.391312743 | 1.583354392 | 0.113340712 | 0.448269131 |
| 0.6963377 | 1.58312298 | 0.113393437 | 0.448434039 |
| 0.20861158 | -1.58293053 | 0.113437299 | 0.448515264 |
| 0.374284673 | -1.582919924 | 0.113439717 | 0.448515264 |
| 0.070989998 | 1.582831463 | 0.113459883 | 0.448515264 |
| 0.582029465 | 1.58282179 | 0.113462089 | 0.448515264 |
| 1.054130941 | 1.582781296 | 0.113471321 | 0.448515264 |
| 0.187762226 | 1.582742513 | 0.113480164 | 0.448515264 |
| 0.095186636 | 1.582444393 | 0.113548157 | 0.448729689 |
| 0.420451643 | 1.582406 | 0.113556916 | 0.448729689 |
| 0.414367466 | -1.582316154 | 0.113577415 | 0.448729689 |
| 0.201281274 | -1.58231112 | 0.113578563 | 0.448729689 |
| 0.10462467 | 1.582110357 | 0.11362438 | 0.448849586 |
| 0.494760023 | 1.582081397 | 0.11363099 | 0.448849586 |
| 0.548362956 | -1.581783378 | 0.113699031 | 0.449074723 |
| 0.924737111 | -1.581575251 | 0.113746568 | 0.449182639 |
| 0.271021002 | -1.581547717 | 0.113752858 | 0.449182639 |
| 0.179080206 | 1.581518654 | 0.113759497 | 0.449182639 |
| 0.077130471 | 1.581458079 | 0.113773337 | 0.449193662 |
| 0.580775126 | 1.581194532 | 0.113833565 | 0.449325953 |
| 0.092551216 | 1.581177401 | 0.113837481 | 0.449325953 |
| 1.156884972 | -1.581166389 | 0.113839998 | 0.449325953 |
| 0.101220855 | -1.581061172 | 0.113864052 | 0.449377268 |
| 0.221621698 | -1.580488525 | 0.113995033 | 0.449850533 |

| | | | |
|---|---|---|---|
| 0.531193265 | 1.580405835 | 0.114013956 | 0.449881544 |
| 0.115203124 | -1.580352496 | 0.114026164 | 0.449886053 |
| 0.063746601 | 1.580043638 | 0.114096873 | 0.450116982 |
| 0.452197205 | 1.579996517 | 0.114107664 | 0.450116982 |
| 0.489104315 | 1.579951793 | 0.114117907 | 0.450116982 |
| 1.00586479 | -1.579885926 | 0.114132993 | 0.450132819 |
| 0.553051504 | -1.579510606 | 0.114218986 | 0.450428276 |
| 0.087204815 | -1.579341046 | 0.114257852 | 0.450523818 |
| 0.307944208 | -1.57930823 | 0.114265375 | 0.450523818 |
| 0.309200185 | -1.579191388 | 0.114292165 | 0.450585749 |
| 0.14335028 | -1.57889658 | 0.114359781 | 0.450808606 |
| 1.465116282 | -1.578708667 | 0.114402896 | 0.450879687 |
| 2.364252141 | -1.57867436 | 0.114410769 | 0.450879687 |
| 0.548528647 | 1.57864265 | 0.114418046 | 0.450879687 |
| 0.087975186 | 1.578603828 | 0.114426956 | 0.450879687 |
| 0.228764467 | -1.578576362 | 0.11443326 | 0.450879687 |
| 0.261941225 | -1.578225761 | 0.114513754 | 0.451153122 |
| 0.385796251 | 1.57815736 | 0.114529463 | 0.451171294 |
| 0.353729661 | 1.578096843 | 0.114543363 | 0.451182336 |
| 0.610357882 | 1.578009047 | 0.114563531 | 0.451218063 |
| 0.354310322 | 1.577538702 | 0.114671624 | 0.451557351 |
| 0.607763839 | 1.577537552 | 0.114671889 | 0.451557351 |
| 0.181827772 | 1.577442771 | 0.11469368 | 0.451599425 |
| 0.620277352 | -1.577135863 | 0.114764267 | 0.451810657 |
| 0.226044096 | -1.577099384 | 0.114772659 | 0.451810657 |
| 1.078852672 | -1.577064585 | 0.114780665 | 0.451810657 |
| 0.118048035 | 1.576967693 | 0.114802959 | 0.451854667 |
| 0.166604544 | -1.576904332 | 0.11481754 | 0.451868312 |
| 0.243206034 | -1.576808499 | 0.114839595 | 0.45191137 |
| 0.273544495 | -1.576665519 | 0.114872508 | 0.451997139 |
| 0.338143671 | -1.576251095 | 0.114967947 | 0.452324465 |
| 0.06438125 | -1.576207692 | 0.114977946 | 0.452324465 |
| 0.232324877 | -1.575979771 | 0.115030465 | 0.452487293 |
| 0.272177077 | -1.575693568 | 0.115096441 | 0.452664143 |
| 0.198038366 | -1.575681845 | 0.115099144 | 0.452664143 |
| 1.127336915 | 1.575600436 | 0.115117916 | 0.452664143 |
| 0.303010106 | 1.575591581 | 0.115119958 | 0.452664143 |
| 0.603256375 | -1.575458439 | 0.115150664 | 0.452710803 |
| 0.959170568 | 1.575396653 | 0.115164916 | 0.452710803 |
| 0.613529516 | -1.575383187 | 0.115168023 | 0.452710803 |
| 0.165548281 | 1.575347036 | 0.115176363 | 0.452710803 |
| 1.409809417 | -1.575169797 | 0.115217257 | 0.452827764 |
| 0.452925069 | -1.574932147 | 0.115272107 | 0.45296676 |
| 0.441861751 | 1.574872266 | 0.115285932 | 0.45296676 |
| 1.506209017 | -1.574871773 | 0.115286045 | 0.45296676 |

| | | | |
|---|---|---|---|
| 2.341401002 | -1.574740891 | 0.115316265 | 0.453030299 |
| 1.910198379 | 1.574705222 | 0.115324502 | 0.453030299 |
| 0.241058644 | 1.574602157 | 0.115348305 | 0.453080028 |
| 0.182144419 | 1.574406854 | 0.11539342 | 0.453213455 |
| 0.662038723 | -1.57387673 | 0.115515951 | 0.453650876 |
| 0.139793506 | 1.573790742 | 0.115535835 | 0.453661321 |
| 0.349254586 | -1.573761182 | 0.115542671 | 0.453661321 |
| 1.379597295 | 1.573720483 | 0.115552084 | 0.453661321 |
| 0.988119401 | 1.573659777 | 0.115566126 | 0.45367264 |
| 0.239862675 | -1.573305774 | 0.115648033 | 0.453930955 |
| 0.991995179 | -1.573278884 | 0.115654257 | 0.453930955 |
| 0.287127927 | -1.573215205 | 0.115668996 | 0.453944983 |
| 0.124249452 | 1.573102871 | 0.115695 | 0.454003216 |
| 0.166983234 | -1.572976763 | 0.115724199 | 0.45407397 |
| 0.079265601 | -1.572886076 | 0.1157452 | 0.454112547 |
| 1.452621284 | 1.572613972 | 0.11580823 | 0.454316001 |
| 0.427448368 | -1.572474512 | 0.115840546 | 0.454362224 |
| 0.316488436 | 1.572431824 | 0.115850439 | 0.454362224 |
| 0.385965109 | 1.572390722 | 0.115859965 | 0.454362224 |
| 0.198824521 | 1.572370231 | 0.115864714 | 0.454362224 |
| 0.472926713 | -1.572247606 | 0.115893139 | 0.454378829 |
| 0.562502564 | -1.572224282 | 0.115898546 | 0.454378829 |
| 0.210404181 | -1.572207334 | 0.115902475 | 0.454378829 |
| 0.194968784 | 1.571987445 | 0.115953463 | 0.454515303 |
| 0.119110984 | 1.57196079 | 0.115959645 | 0.454515303 |
| 0.180510201 | -1.571486129 | 0.116069774 | 0.45483909 |
| 0.180510201 | -1.571486129 | 0.116069774 | 0.45483909 |
| 0.140910617 | -1.57141019 | 0.116087401 | 0.45483909 |
| 1.526330532 | 1.571341539 | 0.116103337 | 0.45483909 |
| 0.453708216 | -1.571332388 | 0.116105462 | 0.45483909 |
| 0.103367838 | 1.571315538 | 0.116109374 | 0.45483909 |
| 0.47496968 | 1.571235724 | 0.116127905 | 0.454867857 |
| 0.235107684 | -1.570953531 | 0.116193443 | 0.455080725 |
| 0.454004414 | 1.57083249 | 0.116221563 | 0.455114023 |
| 0.409401511 | -1.570820572 | 0.116224332 | 0.455114023 |
| 0.167652167 | 1.57068602 | 0.116255598 | 0.455120289 |
| 0.311225297 | 1.570650338 | 0.116263891 | 0.455120289 |
| 0.242690387 | -1.570636806 | 0.116267036 | 0.455120289 |
| 0.244918999 | -1.570621005 | 0.116270708 | 0.455120289 |
| 0.335996858 | 1.570398431 | 0.116322447 | 0.455268547 |
| 0.160643849 | -1.57031575 | 0.116341672 | 0.455268547 |
| 0.398577502 | 1.570234299 | 0.116360613 | 0.455268547 |
| 0.16591704 | 1.570219395 | 0.116364079 | 0.455268547 |
| 1.785972037 | 1.570217278 | 0.116364571 | 0.455268547 |
| 0.132591187 | 1.570112677 | 0.1163889 | 0.455319916 |

| | | | |
|---|---|---|---|
| 0.614285247 | -1.569999951 | 0.116415123 | 0.455378685 |
| 0.153796181 | -1.569944233 | 0.116428086 | 0.45538558 |
| 0.61573721 | -1.569576401 | 0.116513692 | 0.455676578 |
| 1.052300256 | 1.56951173 | 0.116528749 | 0.455691628 |
| 0.208375723 | 1.569309285 | 0.11657589 | 0.455832134 |
| 0.646183975 | -1.569232421 | 0.116593792 | 0.455858295 |
| 0.53310937 | -1.568993023 | 0.116649565 | 0.4560325 |
| 0.474455037 | -1.568924875 | 0.116665445 | 0.456050732 |
| 0.312388607 | -1.568738908 | 0.116708789 | 0.45616527 |
| 0.155855744 | -1.56870289 | 0.116717185 | 0.45616527 |
| 0.432432619 | -1.568388896 | 0.116790401 | 0.45637057 |
| 0.510277908 | -1.56838134 | 0.116792163 | 0.45637057 |
| 1.23366535 | -1.568253 | 0.1168221 | 0.45644368 |
| 0.125610734 | -1.568106693 | 0.116856235 | 0.456533179 |
| 0.107094196 | 1.567953372 | 0.116892015 | 0.456593898 |
| 0.174407487 | -1.56794385 | 0.116894237 | 0.456593898 |
| 0.240540119 | 1.567740166 | 0.116941784 | 0.45673574 |
| 0.111084957 | -1.567566979 | 0.116982223 | 0.456849797 |
| 2.23815509 | 1.5673779 | 0.117026386 | 0.456978373 |
| 1.250738743 | -1.567201698 | 0.117067554 | 0.457093761 |
| 0.181830667 | -1.567155194 | 0.117078421 | 0.457093761 |
| 0.348402267 | 1.566821038 | 0.117156528 | 0.45735479 |
| 0.220012383 | -1.566749822 | 0.11717318 | 0.45736466 |
| 0.464914581 | 1.566684411 | 0.117188476 | 0.45736466 |
| 0.19376717 | 1.566665906 | 0.117192804 | 0.45736466 |
| 0.137828629 | 1.566553608 | 0.117219069 | 0.457403337 |
| 0.120403062 | 1.566527334 | 0.117225214 | 0.457403337 |
| 0.600484648 | 1.56636073 | 0.117264191 | 0.457511513 |
| 0.207433286 | 1.566292351 | 0.117280191 | 0.457530033 |
| 0.577351165 | -1.566193399 | 0.117303348 | 0.457576467 |
| 0.178071965 | 1.565923649 | 0.117366493 | 0.457678513 |
| 0.588325218 | -1.565901354 | 0.117371713 | 0.457678513 |
| 1.880886854 | 1.565888507 | 0.117374721 | 0.457678513 |
| 0.141517889 | -1.565807811 | 0.117393617 | 0.457678513 |
| 0.32176119 | 1.565793829 | 0.117396891 | 0.457678513 |
| 2.022964749 | 1.565768086 | 0.11740292 | 0.457678513 |
| 0.195955177 | -1.565722036 | 0.117413705 | 0.457678513 |
| 0.200285909 | -1.565697028 | 0.117419562 | 0.457678513 |
| 0.103456584 | 1.565553292 | 0.117453232 | 0.457765865 |
| 0.143303055 | -1.565301731 | 0.117512178 | 0.457860177 |
| 0.195676721 | -1.565279677 | 0.117517346 | 0.457860177 |
| 0.281400492 | 1.565247347 | 0.117524924 | 0.457860177 |
| 1.503148106 | 1.565210394 | 0.117533585 | 0.457860177 |
| 0.221997614 | 1.565209748 | 0.117533737 | 0.457860177 |
| 0.095620215 | -1.565142034 | 0.11754961 | 0.45786047 |

| | | | |
|---|---|---|---|
| 0.123894018 | 1.565113347 | 0.117556334 | 0.45786047 |
| 0.470215155 | 1.564950239 | 0.117594577 | 0.457965549 |
| 1.913406993 | -1.564834082 | 0.117621818 | 0.458027763 |
| 0.814956574 | -1.564710578 | 0.117650787 | 0.458064857 |
| 1.115240629 | -1.564697409 | 0.117653876 | 0.458064857 |
| 0.200278606 | 1.564589146 | 0.117679275 | 0.458119876 |
| 0.410841051 | -1.564395981 | 0.117724604 | 0.45825246 |
| 1.458301727 | 1.564146955 | 0.117783061 | 0.45838049 |
| 0.330597921 | -1.564145874 | 0.117783315 | 0.45838049 |
| 0.49036303 | -1.564111794 | 0.117791317 | 0.45838049 |
| 0.298476142 | 1.564027408 | 0.117811132 | 0.458391179 |
| 0.164282537 | -1.564004072 | 0.117816612 | 0.458391179 |
| 0.64066304 | 1.563754939 | 0.11787513 | 0.458493126 |
| 0.24266166 | -1.563750524 | 0.117876167 | 0.458493126 |
| 0.247559976 | -1.56374849 | 0.117876645 | 0.458493126 |
| 0.481568532 | 1.563671868 | 0.117894648 | 0.458519283 |
| 0.287168563 | 1.563466999 | 0.117942792 | 0.458662653 |
| 0.109255944 | 1.563340944 | 0.117972423 | 0.458734005 |
| 0.157655663 | 1.563226654 | 0.117999293 | 0.458768985 |
| 0.482061167 | 1.563206697 | 0.118003985 | 0.458768985 |
| 1.33475849 | -1.562681277 | 0.11812758 | 0.459205581 |
| 0.166924022 | 1.562545345 | 0.118159572 | 0.459286032 |
| 0.487372795 | -1.56245753 | 0.118180243 | 0.459322468 |
| 0.123090573 | -1.562321392 | 0.118212295 | 0.459403125 |
| 0.314772299 | 1.562151507 | 0.118252301 | 0.459514677 |
| 0.100643318 | 1.561987594 | 0.118290912 | 0.459607431 |
| 0.391491608 | 1.561954198 | 0.118298779 | 0.459607431 |
| 0.252467812 | -1.561884983 | 0.118315087 | 0.459626868 |
| 0.766948666 | -1.56169264 | 0.118360414 | 0.459670969 |
| 0.292357037 | 1.561671256 | 0.118365454 | 0.459670969 |
| 0.616253044 | -1.561642526 | 0.118372225 | 0.459670969 |
| 1.512647584 | 1.56163676 | 0.118373584 | 0.459670969 |
| 0.833929101 | 1.561596951 | 0.118382968 | 0.459670969 |
| 0.504289529 | 1.561471194 | 0.118412615 | 0.459742181 |
| 0.170774371 | 1.561397521 | 0.118429986 | 0.45976567 |
| 0.076821187 | 1.561349621 | 0.118441282 | 0.45976567 |
| 0.730124714 | 1.561173739 | 0.118482763 | 0.459882787 |
| 0.296522663 | -1.5611174 | 0.118496053 | 0.459890468 |
| 0.605742431 | 1.560921064 | 0.118542377 | 0.460009574 |
| 1.424881132 | -1.560869052 | 0.118554651 | 0.460009574 |
| 0.180466216 | 1.560827203 | 0.118564527 | 0.460009574 |
| 0.116282684 | 1.560795545 | 0.118571999 | 0.460009574 |
| 0.088666568 | -1.560650553 | 0.118606224 | 0.460061486 |
| 0.374396092 | 1.56064284 | 0.118608045 | 0.460061486 |
| 0.12860614 | 1.560595056 | 0.118619326 | 0.460061486 |

| | | | |
|---|---|---|---|
| 0.392700117 | 1.560435732 | 0.118656946 | 0.460163499 |
| 0.995332138 | -1.560104111 | 0.11873528 | 0.460423369 |
| 0.23027667 | 1.560006179 | 0.118758421 | 0.460469186 |
| 0.255650619 | 1.559916523 | 0.118779609 | 0.460479585 |
| 0.069143469 | 1.559898985 | 0.118783754 | 0.460479585 |
| 0.263574841 | -1.559819278 | 0.118802594 | 0.460508712 |
| 0.164082486 | -1.559700663 | 0.118830636 | 0.460573497 |
| 0.091911689 | 1.559281871 | 0.118929681 | 0.46087387 |
| 0.296703081 | -1.559251966 | 0.118936756 | 0.46087387 |
| 0.383356583 | -1.55922921 | 0.11894214 | 0.46087387 |
| 0.479064165 | -1.559035192 | 0.118988051 | 0.461007831 |
| 0.303221657 | 1.55897893 | 0.119001367 | 0.461015492 |
| 0.093710106 | -1.558840558 | 0.119034122 | 0.461098451 |
| 1.164286125 | 1.558757175 | 0.119053864 | 0.461130989 |
| 0.285368487 | -1.558560176 | 0.119100515 | 0.461258524 |
| 0.191512293 | 1.558522324 | 0.11910948 | 0.461258524 |
| 0.594130276 | 1.558423149 | 0.119132973 | 0.461305562 |
| 0.494112605 | -1.558351055 | 0.119150052 | 0.461327762 |
| 0.343868051 | -1.558153101 | 0.119196959 | 0.461465433 |
| 0.324097521 | -1.557829357 | 0.119273705 | 0.461707473 |
| 0.115885109 | 1.557761147 | 0.119289879 | 0.461707473 |
| 2.420711943 | -1.557745684 | 0.119293546 | 0.461707473 |
| 0.382931205 | -1.557683495 | 0.119308295 | 0.461720603 |
| 0.623058823 | 1.557477581 | 0.119357139 | 0.461865667 |
| 1.018104201 | 1.557242075 | 0.119413022 | 0.462023681 |
| 0.133722534 | -1.557209722 | 0.119420701 | 0.462023681 |
| 0.284660457 | -1.557146865 | 0.11943562 | 0.462037437 |
| 0.101374794 | -1.556852924 | 0.119505408 | 0.462263429 |
| 0.932309822 | -1.556775158 | 0.119523877 | 0.462290887 |
| 0.361450313 | 1.556667288 | 0.119549499 | 0.462337113 |
| 0.213611477 | -1.556629096 | 0.119558572 | 0.462337113 |
| 0.675021413 | -1.556493341 | 0.119590825 | 0.462400944 |
| 0.397293959 | -1.556463885 | 0.119597824 | 0.462400944 |
| 0.688570476 | -1.55632295 | 0.119631317 | 0.462486458 |
| 0.507669084 | -1.555752659 | 0.119766919 | 0.462943939 |
| 1.198602311 | -1.555729512 | 0.119772426 | 0.462943939 |
| 0.274216018 | 1.555594677 | 0.119804505 | 0.463023914 |
| 0.358767353 | 1.55553058 | 0.119819757 | 0.463038846 |
| 0.947541414 | -1.555342293 | 0.11986457 | 0.46313912 |
| 0.626302113 | 1.555302477 | 0.119874048 | 0.46313912 |
| 0.192690113 | 1.555277984 | 0.119879878 | 0.46313912 |
| 0.246965753 | 1.555189687 | 0.1199009 | 0.463176321 |
| 1.195635734 | -1.555014568 | 0.1199426 | 0.46329339 |
| 0.352074295 | -1.554570882 | 0.120048303 | 0.463657633 |
| 0.319319647 | 1.55448556 | 0.120068638 | 0.46368982 |

| | | | |
|---|---|---|---|
| 0.500183255 | -1.554440219 | 0.120079446 | 0.46368982 |
| 0.614743211 | -1.554324852 | 0.120106948 | 0.463751976 |
| 0.995417153 | 1.554120137 | 0.120155763 | 0.463896401 |
| 0.147627072 | -1.554028598 | 0.120177595 | 0.463936638 |
| 0.958045818 | -1.553942547 | 0.120198122 | 0.463971825 |
| 0.084138424 | 1.553883654 | 0.120212172 | 0.463982008 |
| 0.072561776 | 1.553797356 | 0.120232761 | 0.464017429 |
| 0.926985431 | -1.553731666 | 0.120248436 | 0.464033877 |
| 0.487214838 | -1.55367171 | 0.120262744 | 0.464037015 |
| 0.298188243 | 1.553632611 | 0.120272076 | 0.464037015 |
| 0.128291998 | 1.553286843 | 0.120354622 | 0.464311436 |
| 0.462327672 | 1.553160727 | 0.120384741 | 0.464383568 |
| 0.261651341 | -1.553044532 | 0.120412496 | 0.464446568 |
| 0.350257515 | -1.552884025 | 0.120450844 | 0.464550409 |
| 0.545866811 | -1.552774499 | 0.120477017 | 0.46460728 |
| 0.10240528 | 1.552502792 | 0.120541965 | 0.464813659 |
| 0.120757034 | -1.552297336 | 0.120591095 | 0.464959009 |
| 0.179416251 | 1.552018607 | 0.120657772 | 0.465171977 |
| 0.424782804 | 1.551491445 | 0.120783956 | 0.465524002 |
| 0.087219944 | 1.551481821 | 0.12078626 | 0.465524002 |
| 0.204535787 | -1.55146141 | 0.120791148 | 0.465524002 |
| 1.821795002 | -1.551445829 | 0.12079488 | 0.465524002 |
| 0.513926952 | -1.55116826 | 0.120861366 | 0.465736085 |
| 0.14312659 | 1.551036485 | 0.120892941 | 0.465762955 |
| 0.195443135 | 1.550976785 | 0.120907247 | 0.465762955 |
| 0.183605437 | -1.550976775 | 0.12090725 | 0.465762955 |
| 0.581551495 | 1.550892257 | 0.120927506 | 0.465762955 |
| 0.253720072 | 1.550887336 | 0.120928686 | 0.465762955 |
| 0.244978174 | 1.550852345 | 0.120937073 | 0.465762955 |
| 0.11864504 | 1.550594782 | 0.120998823 | 0.46586125 |
| 0.129826101 | 1.550579058 | 0.121002594 | 0.46586125 |
| 0.400572155 | -1.550557964 | 0.121007653 | 0.46586125 |
| 0.140541102 | 1.550546368 | 0.121010433 | 0.46586125 |
| 0.919128892 | 1.550506953 | 0.121019886 | 0.46586125 |
| 0.604667666 | -1.550359038 | 0.121055364 | 0.465910495 |
| 0.347654543 | -1.550349482 | 0.121057657 | 0.465910495 |
| 0.694156715 | -1.5503103 | 0.121067056 | 0.465910495 |
| 0.322238571 | -1.550129368 | 0.121110468 | 0.466033449 |
| 0.159624205 | 1.549887584 | 0.1211685 | 0.466212632 |
| 2.375235693 | -1.549782572 | 0.121193711 | 0.466248864 |
| 0.267966197 | -1.549752832 | 0.121200852 | 0.466248864 |
| 0.30293747 | 1.549623568 | 0.121231893 | 0.466324153 |
| 0.178167446 | -1.549434589 | 0.121277284 | 0.466454624 |
| 1.138370972 | -1.549315637 | 0.121305863 | 0.466520409 |
| 0.080280617 | -1.549119139 | 0.121353083 | 0.466657868 |

| | | | |
| --- | --- | --- | --- |
| 0.432495898 | 1.54892224 | 0.121400414 | 0.466795729 |
| 0.204103764 | 1.548694252 | 0.121455236 | 0.466962364 |
| 0.437935877 | -1.548525755 | 0.121495766 | 0.467074021 |
| 0.645918204 | 1.548198639 | 0.121574479 | 0.467327825 |
| 0.26745046 | -1.548155868 | 0.121584774 | 0.467327825 |
| 1.092505616 | 1.548024724 | 0.121616344 | 0.467376485 |
| 0.466705837 | -1.548007776 | 0.121620424 | 0.467376485 |
| 0.373770041 | -1.54793206 | 0.121638655 | 0.467402365 |
| 0.093223126 | 1.547553308 | 0.12172988 | 0.467708702 |
| 0.33822606 | -1.547494385 | 0.121744077 | 0.467719049 |
| 0.07467254 | 1.547343367 | 0.12178047 | 0.467736288 |
| 0.680683165 | 1.547337931 | 0.12178178 | 0.467736288 |
| 0.221594629 | -1.547253961 | 0.121802019 | 0.467736288 |
| 0.503478039 | 1.54723709 | 0.121806085 | 0.467736288 |
| 0.503478039 | 1.54723709 | 0.121806085 | 0.467736288 |
| 1.050819131 | -1.547176728 | 0.121820636 | 0.467747985 |
| 0.23928757 | 1.546823394 | 0.121905837 | 0.467998287 |
| 0.723711095 | -1.546810921 | 0.121908846 | 0.467998287 |
| 0.177449199 | 1.546692436 | 0.121937428 | 0.468022238 |
| 0.195835422 | -1.54668962 | 0.121938107 | 0.468022238 |
| 0.192120709 | 1.54653942 | 0.121974348 | 0.468115612 |
| 0.365122151 | -1.546493362 | 0.121985462 | 0.468115612 |
| 0.155041628 | -1.546322874 | 0.12202661 | 0.468188271 |
| 0.216338679 | -1.546277345 | 0.122037601 | 0.468188271 |
| 0.394912452 | 1.546271791 | 0.122038942 | 0.468188271 |
| 0.277293287 | -1.545957457 | 0.122114843 | 0.468397191 |
| 0.31391286 | 1.545950842 | 0.12211644 | 0.468397191 |
| 1.098539365 | -1.54587781 | 0.122134081 | 0.468420663 |
| 0.515531814 | -1.545815764 | 0.122149069 | 0.468433959 |
| 0.274492451 | 1.545648352 | 0.122189517 | 0.468544882 |
| 0.563444274 | -1.54559683 | 0.122201967 | 0.468548433 |
| 0.176033252 | 1.545256139 | 0.12228432 | 0.468786668 |
| 0.223953945 | -1.545222298 | 0.122292503 | 0.468786668 |
| 0.58419207 | -1.545196705 | 0.122298691 | 0.468786668 |
| 0.317115571 | -1.54509043 | 0.122324391 | 0.468840979 |
| 0.182098389 | 1.544871906 | 0.12237725 | 0.468999362 |
| 0.782804419 | 1.544754788 | 0.122405587 | 0.469036827 |
| 0.124056209 | 1.54469052 | 0.122421139 | 0.469036827 |
| 0.480101641 | -1.544688473 | 0.122421634 | 0.469036827 |
| 0.144129694 | -1.544618643 | 0.122438534 | 0.469057375 |
| 0.08481283 | -1.544227833 | 0.122533148 | 0.469375612 |
| 2.344435081 | 1.544048661 | 0.122576545 | 0.469497612 |
| 1.02184475 | 1.543894103 | 0.122613989 | 0.469596794 |
| 0.303736867 | 1.543823811 | 0.122631021 | 0.469617789 |
| 0.567702261 | 1.543771182 | 0.122643775 | 0.469622396 |

| | | | |
|---|---|---|---|
| 0.113207413 | 1.543548167 | 0.12269783 | 0.469785138 |
| 0.62868096 | -1.543413224 | 0.122730547 | 0.469866157 |
| 0.174071348 | -1.543274304 | 0.122764236 | 0.469883766 |
| 0.258828547 | 1.543213926 | 0.122778879 | 0.469883766 |
| 0.408011329 | 1.543208943 | 0.122780088 | 0.469883766 |
| 0.207932357 | -1.543166282 | 0.122790436 | 0.469883766 |
| 0.299409636 | -1.543155994 | 0.122792932 | 0.469883766 |
| 0.297359042 | -1.542948788 | 0.122843202 | 0.470031894 |
| 0.526539822 | 1.542845287 | 0.122868319 | 0.470083758 |
| 1.437559839 | -1.542582906 | 0.122932008 | 0.470268379 |
| 0.145129673 | 1.542551197 | 0.122939707 | 0.470268379 |
| 0.446090344 | -1.542324952 | 0.122994649 | 0.470411993 |
| 0.123119252 | -1.542301309 | 0.123000391 | 0.470411993 |
| 0.633604806 | -1.542157224 | 0.123035392 | 0.470450978 |
| 1.55249744 | -1.542117595 | 0.12304502 | 0.470450978 |
| 0.399866751 | 1.542116454 | 0.123045297 | 0.470450978 |
| 0.647906482 | 1.541550575 | 0.123182844 | 0.470932588 |
| 1.859522135 | 1.541495264 | 0.123196295 | 0.470939729 |
| 0.13329151 | 1.541263881 | 0.123252576 | 0.471036088 |
| 0.379866065 | 1.541252127 | 0.123255435 | 0.471036088 |
| 0.190180158 | -1.541248745 | 0.123256258 | 0.471036088 |
| 0.852162851 | 1.54118175 | 0.123272558 | 0.471054103 |
| 0.577863257 | 1.541077863 | 0.123297837 | 0.471100767 |
| 0.344046964 | 1.541036334 | 0.123307943 | 0.471100767 |
| 0.537201649 | 1.540478561 | 0.123443745 | 0.471575286 |
| 0.090755407 | 1.540369927 | 0.123470207 | 0.471632065 |
| 0.537284831 | -1.540181068 | 0.123516223 | 0.471763514 |
| 0.078791187 | 1.540108729 | 0.123533852 | 0.471786527 |
| 0.35243449 | -1.539972167 | 0.123567138 | 0.471858103 |
| 0.222194851 | 1.539936613 | 0.123575805 | 0.471858103 |
| 1.925528116 | -1.539804064 | 0.123608121 | 0.471937176 |
| 1.130202479 | 1.539747711 | 0.123621862 | 0.471945321 |
| 0.535946211 | 1.539687354 | 0.123636581 | 0.471957197 |
| 0.16339957 | -1.539537294 | 0.12367318 | 0.472052588 |
| 0.423690299 | 1.539368449 | 0.123714372 | 0.472141898 |
| 1.073388083 | -1.539346188 | 0.123719804 | 0.472141898 |
| 0.226659876 | 1.539260421 | 0.123740732 | 0.472177446 |
| 2.452550533 | 1.538988952 | 0.123806993 | 0.472385955 |
| 1.528939379 | -1.53891371 | 0.123825364 | 0.472391385 |
| 0.081343244 | 1.538887949 | 0.123831654 | 0.472391385 |
| 0.286271397 | -1.53884028 | 0.123843294 | 0.472391465 |
| 0.508026796 | 1.538762265 | 0.123862345 | 0.472419815 |
| 0.271627475 | 1.538698936 | 0.123877812 | 0.47243449 |
| 0.177354417 | 1.538371644 | 0.123957771 | 0.472663654 |
| 0.795385283 | -1.538357808 | 0.123961152 | 0.472663654 |

| | | | |
| --- | --- | --- | --- |
| 0.508080302 | 1.537861311 | 0.124082529 | 0.473082095 |
| 0.18082333 | -1.537742039 | 0.124111701 | 0.473148947 |
| 0.178260026 | -1.537659521 | 0.124131886 | 0.473181532 |
| 0.325326378 | -1.537471114 | 0.124177983 | 0.473312876 |
| 0.278920819 | -1.537415831 | 0.124191512 | 0.473320069 |
| 0.636945379 | 1.537097241 | 0.124269498 | 0.473559629 |
| 0.978718182 | 1.537063895 | 0.124277663 | 0.473559629 |
| 0.687847172 | 1.536891242 | 0.124319944 | 0.473676347 |
| 0.370984534 | -1.536817475 | 0.124338013 | 0.473700799 |
| 0.38976111 | 1.536659218 | 0.124376783 | 0.473804107 |
| 0.200403724 | -1.536562593 | 0.124400459 | 0.473849902 |
| 0.240371827 | 1.536473399 | 0.124422317 | 0.473861279 |
| 0.458132146 | -1.53645529 | 0.124426755 | 0.473861279 |
| 0.312201886 | 1.536387818 | 0.124443293 | 0.473879872 |
| 0.562888136 | 1.536329856 | 0.124457501 | 0.473889591 |
| 0.245349784 | -1.536221091 | 0.124484165 | 0.473946735 |
| 0.216880933 | 1.536145562 | 0.124502684 | 0.473972858 |
| 0.245410834 | -1.535982626 | 0.124542641 | 0.474080584 |
| 0.184744838 | -1.535891844 | 0.124564909 | 0.474120788 |
| 0.245469107 | -1.535844489 | 0.124576526 | 0.474120788 |
| 0.070292054 | -1.535562972 | 0.124645602 | 0.47433928 |
| 1.880604995 | -1.535287655 | 0.124713185 | 0.474552053 |
| 0.194894791 | 1.534982232 | 0.124788192 | 0.474793031 |
| 0.170044623 | -1.534308564 | 0.12495376 | 0.475310181 |
| 0.490898389 | -1.534287399 | 0.124958964 | 0.475310181 |
| 0.457493529 | -1.534286504 | 0.124959184 | 0.475310181 |
| 0.266583243 | -1.534199794 | 0.124980508 | 0.47534682 |
| 0.191444392 | -1.534085776 | 0.125008552 | 0.475409008 |
| 0.23178014 | -1.534026433 | 0.12502315 | 0.475420055 |
| 0.223072269 | -1.533965572 | 0.125038123 | 0.475432525 |
| 1.164396225 | 1.533854868 | 0.125065361 | 0.475491627 |
| 1.574821194 | 1.533713709 | 0.1251001 | 0.475572321 |
| 1.028211383 | 1.533673569 | 0.125109979 | 0.475572321 |
| 0.092615902 | -1.533605107 | 0.125126831 | 0.475591913 |
| 0.142468495 | -1.533490446 | 0.125155059 | 0.475600563 |
| 0.114228043 | 1.533441853 | 0.125167023 | 0.475600563 |
| 0.970208044 | -1.533415818 | 0.125173434 | 0.475600563 |
| 0.263122029 | 1.533396972 | 0.125178074 | 0.475600563 |
| 1.533142007 | -1.533342025 | 0.125191605 | 0.475600563 |
| 0.141197112 | -1.53331081 | 0.125199292 | 0.475600563 |
| 0.283229268 | -1.53325587 | 0.125212823 | 0.475604335 |
| 0.225655546 | 1.533211789 | 0.125223681 | 0.475604335 |
| 0.291397198 | 1.533075557 | 0.125257239 | 0.475687356 |
| 0.750379278 | 1.532964303 | 0.125284651 | 0.475747019 |
| 0.248002906 | -1.532594722 | 0.125375743 | 0.476048464 |

| | | | |
| --- | --- | --- | --- |
| 0.401526707 | -1.532513427 | 0.125395787 | 0.47608011 |
| 0.414286377 | 1.532401395 | 0.125423413 | 0.476140536 |
| 0.65104356 | -1.531975815 | 0.125528403 | 0.476441416 |
| 0.236504881 | 1.531960445 | 0.125532196 | 0.476441416 |
| 0.196855219 | 1.531937635 | 0.125537825 | 0.476441416 |
| 0.070084205 | -1.531799432 | 0.125571936 | 0.476524698 |
| 0.397977881 | 1.531753764 | 0.12558321 | 0.476524698 |
| 1.468983876 | -1.531576224 | 0.125627043 | 0.476646541 |
| 0.358336187 | 1.531430792 | 0.125662959 | 0.476669196 |
| 1.834455599 | 1.531415208 | 0.125666808 | 0.476669196 |
| 0.303581131 | -1.531409628 | 0.125668186 | 0.476669196 |
| 1.026163471 | -1.53116083 | 0.125729649 | 0.476857842 |
| 0.370142108 | -1.531002973 | 0.125768658 | 0.4769613 |
| 0.184583373 | -1.530782982 | 0.125823037 | 0.477102171 |
| 0.519022321 | 1.530757759 | 0.125829273 | 0.477102171 |
| 0.683942157 | -1.530221312 | 0.125961958 | 0.477560731 |
| 0.521280882 | -1.529819016 | 0.126061533 | 0.477849135 |
| 0.521280882 | -1.529819016 | 0.126061533 | 0.477849135 |
| 0.129355178 | -1.529717981 | 0.126086551 | 0.477899412 |
| 0.28329059 | -1.529559537 | 0.126125791 | 0.478003582 |
| 1.827419359 | -1.529506242 | 0.126138993 | 0.478009057 |
| 0.426714788 | -1.529316256 | 0.126186062 | 0.478142861 |
| 0.746206304 | 1.528823135 | 0.126308295 | 0.478518504 |
| 0.348456812 | -1.528800691 | 0.126313861 | 0.478518504 |
| 0.286512974 | -1.528769922 | 0.126321491 | 0.478518504 |
| 0.595920164 | 1.528702113 | 0.126338308 | 0.478518504 |
| 0.166722699 | 1.528678988 | 0.126344044 | 0.478518504 |
| 0.137906658 | 1.528406479 | 0.126411647 | 0.478729951 |
| 0.208752322 | 1.528337928 | 0.126428657 | 0.478749777 |
| 0.230432491 | 1.528206568 | 0.126461259 | 0.478750265 |
| 1.934856542 | -1.528205105 | 0.126461622 | 0.478750265 |
| 0.164024283 | 1.528195074 | 0.126464111 | 0.478750265 |
| 0.318101053 | -1.528025797 | 0.126506133 | 0.478864758 |
| 0.395138695 | 1.527949341 | 0.126525116 | 0.478892029 |
| 0.401151894 | 1.527765247 | 0.126570834 | 0.479020475 |
| 2.361310643 | 1.527471162 | 0.126643893 | 0.479208531 |
| 0.247916954 | 1.527470343 | 0.126644096 | 0.479208531 |
| 1.523213685 | 1.527296502 | 0.126687299 | 0.479327396 |
| 0.120231296 | 1.52718388 | 0.126715294 | 0.479388704 |
| 0.451748705 | -1.527071388 | 0.126743261 | 0.479449897 |
| 0.179953939 | 1.52695815 | 0.126771418 | 0.479511799 |
| 0.090863776 | 1.526869982 | 0.126793345 | 0.479550124 |
| 0.473967264 | -1.526741631 | 0.126825271 | 0.479626255 |
| 0.253271745 | 1.526507192 | 0.126883601 | 0.479751418 |
| 0.240634068 | -1.526479273 | 0.126890548 | 0.479751418 |

| | | | |
| --- | --- | --- | --- |
| 0.806969096 | -1.526466344 | 0.126893766 | 0.479751418 |
| 0.180452542 | -1.526323249 | 0.126929381 | 0.479829488 |
| 0.315055946 | -1.52628855 | 0.126938019 | 0.479829488 |
| 0.088778998 | 1.526152192 | 0.126971966 | 0.479913193 |
| 0.159016373 | -1.525871023 | 0.127041988 | 0.480133219 |
| 3.073860939 | 1.525806806 | 0.127057985 | 0.480137155 |
| 0.182468237 | -1.525699683 | 0.127084673 | 0.480137155 |
| 0.2144847 | -1.525639434 | 0.127099686 | 0.480137155 |
| 0.465892904 | -1.525630085 | 0.127102015 | 0.480137155 |
| 0.43107314 | -1.525629842 | 0.127102076 | 0.480137155 |
| 0.305533086 | -1.525479923 | 0.127139437 | 0.480227969 |
| 0.170574805 | 1.525438593 | 0.127149739 | 0.480227969 |
| 0.241259865 | -1.525313264 | 0.127180981 | 0.480301349 |
| 0.404312434 | -1.525191184 | 0.127211419 | 0.480371679 |
| 1.251297134 | -1.525076971 | 0.1272399 | 0.480434609 |
| 1.076835296 | 1.524950774 | 0.127271376 | 0.480508832 |
| 1.058902058 | 1.524850431 | 0.127296408 | 0.480519567 |
| 0.455324812 | -1.52484327 | 0.127298194 | 0.480519567 |
| 0.688147114 | -1.524797253 | 0.127309675 | 0.480519567 |
| 0.312514778 | -1.524622682 | 0.127353237 | 0.480639367 |
| 0.138315068 | 1.524557207 | 0.127369578 | 0.480656422 |
| 0.096140344 | -1.524430522 | 0.1274012 | 0.480731138 |
| 0.201254517 | -1.52426823 | 0.12744172 | 0.480839407 |
| 0.118842063 | 1.524214856 | 0.127455048 | 0.480845072 |
| 0.483102996 | -1.524070471 | 0.127491108 | 0.480928406 |
| 0.329194466 | -1.524012027 | 0.127505707 | 0.480928406 |
| 0.106049122 | -1.523984341 | 0.127512623 | 0.480928406 |
| 0.837369264 | -1.52380959 | 0.127556283 | 0.481020278 |
| 0.150290967 | -1.523792141 | 0.127560643 | 0.481020278 |
| 0.104866305 | 1.523674527 | 0.127590036 | 0.481086495 |
| 0.587727111 | 1.523556541 | 0.127619526 | 0.48115307 |
| 0.59825997 | -1.523178775 | 0.127713985 | 0.481399628 |
| 0.868513834 | -1.523153369 | 0.127720339 | 0.481399628 |
| 0.175618279 | 1.523152953 | 0.127720443 | 0.481399628 |
| 0.612037563 | -1.522889585 | 0.127786332 | 0.481581542 |
| 0.622231672 | -1.522865349 | 0.127792396 | 0.481581542 |
| 0.082018435 | 1.522734505 | 0.127825142 | 0.481660297 |
| 0.329406389 | 1.522523991 | 0.127877839 | 0.481814212 |
| 0.244017521 | 1.522351774 | 0.127920962 | 0.48193203 |
| 0.436183264 | -1.522227083 | 0.127952191 | 0.482005021 |
| 1.423913353 | 1.521710961 | 0.12808152 | 0.482306735 |
| 0.085429291 | 1.521703102 | 0.12808349 | 0.482306735 |
| 0.177933631 | -1.521647061 | 0.128097539 | 0.482306735 |
| 0.451576468 | -1.521643108 | 0.12809853 | 0.482306735 |
| 1.217125155 | 1.521635513 | 0.128100434 | 0.482306735 |

| | | | |
|---|---|---|---|
| 0.36518724 | -1.521623448 | 0.128103459 | 0.482306735 |
| 0.200926325 | -1.521317726 | 0.128180124 | 0.482509564 |
| 0.143842354 | -1.52130287 | 0.12818385 | 0.482509564 |
| 0.440597765 | 1.521266657 | 0.128192934 | 0.482509564 |
| 0.410411522 | -1.521063513 | 0.1282439 | 0.482604319 |
| 0.650570657 | -1.521025345 | 0.128253477 | 0.482604319 |
| 0.477160979 | 1.521021982 | 0.128254321 | 0.482604319 |
| 0.492229675 | 1.520977085 | 0.128265588 | 0.482604319 |
| 0.388225534 | 1.520765766 | 0.128318628 | 0.482671188 |
| 0.137509441 | -1.520753961 | 0.128321592 | 0.482671188 |
| 0.136219665 | 1.520728019 | 0.128328104 | 0.482671188 |
| 0.370201169 | -1.520714054 | 0.12833161 | 0.482671188 |
| 0.198882655 | -1.520669813 | 0.128342718 | 0.482671188 |
| 1.149610506 | -1.520581612 | 0.128364864 | 0.482709827 |
| 0.116183775 | 1.520503273 | 0.128384537 | 0.482739156 |
| 0.160021188 | -1.520446959 | 0.12839868 | 0.48274769 |
| 1.832336888 | -1.520330486 | 0.128427936 | 0.482813038 |
| 0.182079283 | 1.520214001 | 0.1284572 | 0.482878404 |
| 0.399802707 | -1.52011029 | 0.128483259 | 0.482931713 |
| 0.321501545 | -1.519593297 | 0.128613224 | 0.483375527 |
| 0.69685148 | 1.519507655 | 0.128634763 | 0.483411792 |
| 0.173470786 | -1.519176911 | 0.128717971 | 0.483679786 |
| 0.159297369 | 1.519031866 | 0.128754475 | 0.483772244 |
| 0.627835353 | 1.518758675 | 0.128823251 | 0.483985932 |
| 0.308217202 | -1.518560259 | 0.128873221 | 0.48412893 |
| 0.334538156 | -1.518417313 | 0.12890923 | 0.484219464 |
| 0.500363158 | -1.518260329 | 0.128948784 | 0.484244729 |
| 0.077850366 | 1.518207341 | 0.128962137 | 0.484244729 |
| 1.103154642 | -1.518203751 | 0.128963042 | 0.484244729 |
| 0.255392736 | -1.518201549 | 0.128963597 | 0.484244729 |
| 0.26582611 | 1.518147456 | 0.12897723 | 0.484251197 |
| 0.371000894 | -1.518066238 | 0.128997701 | 0.484283337 |
| 0.146619109 | -1.517991855 | 0.129016452 | 0.484309012 |
| 0.547373018 | 1.517806159 | 0.129063272 | 0.48444004 |
| 0.222930733 | 1.51766404 | 0.129099114 | 0.484483152 |
| 0.755001297 | -1.517651712 | 0.129102223 | 0.484483152 |
| 0.320598892 | -1.517618874 | 0.129110506 | 0.484483152 |
| 1.370412484 | -1.517388653 | 0.129168587 | 0.484656369 |
| 0.462055488 | -1.517168723 | 0.129224091 | 0.484819884 |
| 0.30946838 | -1.517045904 | 0.129255095 | 0.48489146 |
| 0.164659129 | 1.51691679 | 0.129287694 | 0.484953598 |
| 0.147838978 | -1.516880169 | 0.129296941 | 0.484953598 |
| 0.273673461 | -1.516785067 | 0.129320958 | 0.484953598 |
| 0.142503473 | 1.516757317 | 0.129327967 | 0.484953598 |
| 0.422353065 | -1.516744134 | 0.129331297 | 0.484953598 |

| | | | |
|---|---|---|---|
| 0.361056405 | -1.516660704 | 0.12935237 | 0.484978103 |
| 0.310724237 | -1.516623818 | 0.129361688 | 0.484978103 |
| 0.076321702 | 1.51643365 | 0.129409736 | 0.485113501 |
| 0.185134068 | -1.516342679 | 0.129432725 | 0.485154949 |
| 0.42851677 | 1.51597307 | 0.129526162 | 0.485406401 |
| 0.483164957 | 1.515969484 | 0.129527069 | 0.485406401 |
| 0.306854368 | -1.515935648 | 0.129535625 | 0.485406401 |
| 1.041320402 | 1.51573575 | 0.129586184 | 0.485510788 |
| 1.213009376 | -1.515692686 | 0.129597078 | 0.485510788 |
| 0.212428568 | 1.515683879 | 0.129599306 | 0.485510788 |
| 0.639327072 | -1.515550045 | 0.129633167 | 0.485539836 |
| 0.332544449 | -1.515513918 | 0.129642308 | 0.485539836 |
| 0.278983537 | 1.515511635 | 0.129642886 | 0.485539836 |
| 1.026890613 | -1.515392818 | 0.129672955 | 0.485607719 |
| 0.157268474 | 1.51529078 | 0.129698782 | 0.485659706 |
| 0.445375925 | -1.515172527 | 0.129728718 | 0.48568953 |
| 0.084549549 | 1.515164943 | 0.129730638 | 0.48568953 |
| 0.373104726 | -1.514963925 | 0.12978154 | 0.485805754 |
| 0.19605103 | 1.51492044 | 0.129792553 | 0.485805754 |
| 0.09535758 | 1.514900797 | 0.129797528 | 0.485805754 |
| 0.56887516 | 1.514703019 | 0.12984763 | 0.485948539 |
| 0.409121022 | -1.514636869 | 0.12986439 | 0.485966531 |
| 0.351842476 | 1.514528938 | 0.12989174 | 0.486003779 |
| 0.375352432 | -1.514456376 | 0.12991013 | 0.486003779 |
| 1.016257666 | 1.514456084 | 0.129910204 | 0.486003779 |
| 0.182863119 | -1.514295251 | 0.129950973 | 0.486111569 |
| 1.015862461 | 1.514194576 | 0.129976497 | 0.48616232 |
| 0.153169814 | 1.514045275 | 0.130014357 | 0.486259196 |
| 0.238739815 | 1.513858667 | 0.130061689 | 0.486391479 |
| 0.496909025 | 1.513693735 | 0.130103535 | 0.486429818 |
| 0.271820159 | -1.513692258 | 0.13010391 | 0.486429818 |
| 0.986015944 | 1.513676796 | 0.130107833 | 0.486429818 |
| 0.290523338 | 1.513538899 | 0.130142828 | 0.486515916 |
| 0.078039588 | 1.513453903 | 0.130164402 | 0.486551829 |
| 0.161513187 | 1.513345464 | 0.13019193 | 0.486609992 |
| 0.171681703 | -1.513145857 | 0.130242614 | 0.486695695 |
| 0.407157638 | -1.513126503 | 0.130247529 | 0.486695695 |
| 0.230589753 | -1.513113736 | 0.130250771 | 0.486695695 |
| 0.275342867 | -1.512692186 | 0.130357865 | 0.487051101 |
| 0.273369375 | 1.512566527 | 0.130389802 | 0.48706947 |
| 0.274842867 | -1.512496161 | 0.130407689 | 0.48706947 |
| 0.992364279 | -1.51248764 | 0.130409855 | 0.48706947 |
| 0.254643939 | -1.512484314 | 0.1304107 | 0.48706947 |
| 0.115383386 | 1.512352916 | 0.130444106 | 0.487133467 |
| 1.41850895 | -1.512322666 | 0.130451798 | 0.487133467 |

| | | | |
|---|---|---|---|
| 0.430970155 | 1.512208941 | 0.130480717 | 0.487182348 |
| 0.130707665 | -1.512176952 | 0.130488853 | 0.487182348 |
| 0.115100685 | 1.512089757 | 0.13051103 | 0.487220408 |
| 0.247282168 | 1.512021788 | 0.13052832 | 0.487240216 |
| 0.124484377 | 1.511830311 | 0.130577036 | 0.487377319 |
| 1.431112278 | 1.51173933 | 0.130600189 | 0.487418991 |
| 1.831841333 | 1.511677055 | 0.130616039 | 0.4874334 |
| 0.408634059 | 1.511594436 | 0.130637068 | 0.487467136 |
| 0.590022799 | 1.511462848 | 0.130670567 | 0.487547392 |
| 0.563994118 | -1.511386236 | 0.130690074 | 0.48757543 |
| 2.415637889 | -1.51124635 | 0.130725697 | 0.487663584 |
| 0.10230249 | 1.511075651 | 0.130769178 | 0.48778103 |
| 0.668073109 | -1.510920766 | 0.130808639 | 0.487883465 |
| 0.12086491 | -1.510620261 | 0.130885229 | 0.488107211 |
| 0.18952683 | -1.510591194 | 0.130892639 | 0.488107211 |
| 0.682403831 | -1.510517697 | 0.130911377 | 0.488132316 |
| 1.108674492 | -1.510367598 | 0.130949652 | 0.488198074 |
| 0.199115611 | -1.510315637 | 0.130962903 | 0.488198074 |
| 1.979341306 | 1.51030728 | 0.130965035 | 0.488198074 |
| 0.157876511 | -1.510256258 | 0.130978049 | 0.488201824 |
| 0.333117817 | 1.51020762 | 0.130990455 | 0.488203311 |
| 0.9396298 | -1.510152055 | 0.131004629 | 0.488211386 |
| 0.353937093 | 1.510074934 | 0.131024305 | 0.488239957 |
| 0.180052151 | -1.509970019 | 0.131051074 | 0.488292361 |
| 0.422556218 | 1.509925688 | 0.131062387 | 0.488292361 |
| 0.689304355 | 1.509662367 | 0.131129599 | 0.488498004 |
| 0.204630942 | -1.509593919 | 0.131147074 | 0.488518345 |
| 0.4177125 | -1.509484191 | 0.131175092 | 0.488546992 |
| 0.484560702 | 1.509445751 | 0.131184909 | 0.488546992 |
| 0.703452225 | -1.509373137 | 0.131203454 | 0.488546992 |
| 0.703452225 | -1.509373137 | 0.131203454 | 0.488546992 |
| 0.099791988 | 1.509308982 | 0.13121984 | 0.488546992 |
| 0.457557428 | -1.509254755 | 0.131233692 | 0.488546992 |
| 0.139679838 | 1.50923446 | 0.131238877 | 0.488546992 |
| 0.393913685 | -1.509132339 | 0.131264967 | 0.488599379 |
| 0.231530931 | 1.508884083 | 0.131328408 | 0.488719187 |
| 0.244489278 | 1.508864973 | 0.131333293 | 0.488719187 |
| 0.345395707 | 1.50877904 | 0.131355259 | 0.488719187 |
| 0.653980513 | -1.508757151 | 0.131360855 | 0.488719187 |
| 0.202946335 | 1.508743769 | 0.131364276 | 0.488719187 |
| 0.156049019 | -1.508724212 | 0.131369275 | 0.488719187 |
| 0.278395995 | -1.508472718 | 0.131433584 | 0.488832535 |
| 0.750369769 | -1.508469359 | 0.131434443 | 0.488832535 |
| 0.95845441 | 1.508451649 | 0.131438973 | 0.488832535 |
| 0.212798794 | -1.508416997 | 0.131447836 | 0.488832535 |

| | | | |
|---|---|---|---|
| 0.323346784 | 1.508212781 | 0.131500077 | 0.488982087 |
| 0.206685617 | 1.508009906 | 0.131551992 | 0.48909831 |
| 0.301359282 | 1.507996622 | 0.131555392 | 0.48909831 |
| 0.303562672 | -1.507738742 | 0.131621406 | 0.489298996 |
| 0.155942956 | 1.507387042 | 0.131711478 | 0.489589073 |
| 0.194425115 | -1.507145707 | 0.131773313 | 0.489774145 |
| 0.122374171 | 1.506987544 | 0.13181385 | 0.48984746 |
| 0.359140139 | 1.50697473 | 0.131817135 | 0.48984746 |
| 0.785176625 | -1.506861909 | 0.131846057 | 0.48985659 |
| 0.215232994 | 1.506851572 | 0.131848707 | 0.48985659 |
| 0.30819491 | 1.506824156 | 0.131855736 | 0.48985659 |
| 0.122463874 | 1.506600739 | 0.131913028 | 0.490019372 |
| 0.088698869 | 1.506559298 | 0.131923657 | 0.490019372 |
| 1.105200316 | -1.50647966 | 0.131944085 | 0.490027228 |
| 0.249494954 | 1.506457081 | 0.131949877 | 0.490027228 |
| 0.923424533 | -1.506256223 | 0.132001411 | 0.490173841 |
| 0.275321121 | 1.506130165 | 0.132033762 | 0.490249197 |
| 2.439750216 | 1.506040513 | 0.132056774 | 0.490289866 |
| 0.167464429 | -1.505930277 | 0.132085073 | 0.490350156 |
| 0.630520438 | 1.505851486 | 0.132105303 | 0.49037034 |
| 0.650193191 | -1.505815154 | 0.132114632 | 0.49037034 |
| 0.19548663 | -1.505588508 | 0.13217284 | 0.490521168 |
| 1.434900077 | 1.505534306 | 0.132186764 | 0.490521168 |
| 0.109520802 | 1.50551602 | 0.132191461 | 0.490521168 |
| 1.068100106 | -1.505440828 | 0.132210779 | 0.490548079 |
| 0.473699997 | -1.505350079 | 0.132234096 | 0.490589824 |
| 0.258994138 | 1.505187946 | 0.132275763 | 0.490677119 |
| 0.399605679 | -1.505164606 | 0.132281762 | 0.490677119 |
| 0.245063699 | -1.505042976 | 0.132313028 | 0.490683553 |
| 0.211163074 | -1.505007536 | 0.132322139 | 0.490683553 |
| 0.073838221 | -1.504968884 | 0.132332077 | 0.490683553 |
| 0.382377223 | -1.504947046 | 0.132337692 | 0.490683553 |
| 1.101924145 | -1.504923133 | 0.13234384 | 0.490683553 |
| 0.194128297 | -1.50481855 | 0.132370733 | 0.490738513 |
| 0.381198004 | 1.504735757 | 0.132392026 | 0.490739509 |
| 0.366950195 | 1.504670055 | 0.132408926 | 0.490739509 |
| 0.63710657 | 1.504638315 | 0.13241709 | 0.490739509 |
| 0.332596319 | -1.504629795 | 0.132419282 | 0.490739509 |
| 0.284704496 | -1.504471327 | 0.132460051 | 0.490845857 |
| 0.152973777 | 1.50430492 | 0.132502873 | 0.490917767 |
| 0.12680185 | 1.504302074 | 0.132503605 | 0.490917767 |
| 0.246632649 | 1.504237666 | 0.132520183 | 0.490934449 |
| 1.586958601 | 1.504132324 | 0.132547299 | 0.490990167 |
| 0.369052564 | 1.504053314 | 0.13256764 | 0.49102078 |
| 0.552752715 | 1.503842161 | 0.132622013 | 0.491091284 |

| | | | |
|---|---|---|---|
| 1.831931731 | -1.503791886 | 0.132634961 | 0.491091284 |
| 0.24538867 | 1.503778816 | 0.132638328 | 0.491091284 |
| 1.603203491 | 1.503752194 | 0.132645184 | 0.491091284 |
| 0.179439672 | 1.503706913 | 0.132656849 | 0.491091284 |
| 0.473968756 | -1.503686724 | 0.132662049 | 0.491091284 |
| 0.284389404 | 1.503651105 | 0.132671225 | 0.491091284 |
| 0.179580205 | 1.503474623 | 0.132716696 | 0.491214878 |
| 0.396330634 | -1.503396282 | 0.132736885 | 0.491224809 |
| 0.111697457 | 1.503370447 | 0.132743543 | 0.491224809 |
| 0.224424197 | -1.503252991 | 0.132773817 | 0.491254324 |
| 0.068575349 | -1.503245749 | 0.132775684 | 0.491254324 |
| 0.793911928 | -1.503073086 | 0.132820198 | 0.491374306 |
| 2.402118046 | 1.502927629 | 0.132857707 | 0.491413703 |
| 0.673911343 | -1.502923173 | 0.132858857 | 0.491413703 |
| 0.125493923 | -1.502891183 | 0.132867107 | 0.491413703 |
| 0.102653088 | -1.50259956 | 0.132942337 | 0.49164722 |
| 0.077395963 | 1.502503388 | 0.132967154 | 0.491694273 |
| 2.367087071 | 1.502316545 | 0.133015378 | 0.491827867 |
| 1.827160441 | 1.501965287 | 0.133106074 | 0.492118464 |
| 0.261246138 | 1.501791094 | 0.133151069 | 0.492240059 |
| 0.187871688 | 1.501617906 | 0.133195816 | 0.492360715 |
| 0.163614814 | 1.501538664 | 0.133216294 | 0.492365797 |
| 0.213570196 | -1.501456524 | 0.133237523 | 0.492365797 |
| 0.270076578 | -1.501430464 | 0.133244259 | 0.492365797 |
| 0.576323929 | 1.501387774 | 0.133255294 | 0.492365797 |
| 1.894329758 | 1.501378309 | 0.133257741 | 0.492365797 |
| 0.305751629 | -1.501234762 | 0.133294852 | 0.49244052 |
| 0.340556677 | -1.501206388 | 0.133302188 | 0.49244052 |
| 0.381103429 | 1.501084246 | 0.133333773 | 0.492461425 |
| 0.100680429 | -1.500995283 | 0.133356782 | 0.492461425 |
| 0.290795702 | -1.500964062 | 0.133364857 | 0.492461425 |
| 0.105048135 | 1.500930501 | 0.133373538 | 0.492461425 |
| 0.185978512 | -1.500915738 | 0.133377357 | 0.492461425 |
| 0.29354171 | -1.500903508 | 0.133380521 | 0.492461425 |
| 1.948920373 | 1.500769331 | 0.133415234 | 0.492544862 |
| 0.255745371 | 1.500444709 | 0.133499246 | 0.492780019 |
| 0.638975197 | -1.500429547 | 0.13350317 | 0.492780019 |
| 0.172020577 | -1.500213641 | 0.133559071 | 0.492911634 |
| 0.430912484 | -1.500155862 | 0.133574034 | 0.492911634 |
| 0.230940411 | -1.500151367 | 0.133575198 | 0.492911634 |
| 0.935334657 | -1.499851813 | 0.133652793 | 0.493139912 |
| 1.916489229 | -1.49981734 | 0.133661724 | 0.493139912 |
| 0.298278365 | -1.499772103 | 0.133673446 | 0.493139912 |
| 0.577801142 | 1.499561222 | 0.133728099 | 0.493249394 |
| 1.001826471 | 1.499515142 | 0.133740043 | 0.493249394 |

| | | | |
|---|---|---|---|
| 0.382663559 | 1.499486712 | 0.133747413 | 0.493249394 |
| 0.995887493 | 1.499470371 | 0.133751649 | 0.493249394 |
| 0.371021291 | -1.499378051 | 0.133775584 | 0.493288422 |
| 0.121310451 | 1.49933596 | 0.133786498 | 0.493288422 |
| 0.183453267 | 1.499135574 | 0.133838465 | 0.493435282 |
| 1.378569965 | -1.499010748 | 0.133870844 | 0.493496848 |
| 0.620302925 | 1.498977616 | 0.133879439 | 0.493496848 |
| 0.082651336 | 1.498804237 | 0.133924425 | 0.49361792 |
| 0.369142132 | 1.498744165 | 0.133940015 | 0.493629891 |
| 0.581752666 | -1.498676207 | 0.133957652 | 0.493629891 |
| 1.981806148 | -1.49865138 | 0.133964096 | 0.493629891 |
| 0.221987376 | -1.498157162 | 0.134092423 | 0.494057971 |
| 0.56032333 | 1.49809994 | 0.134107287 | 0.494067965 |
| 0.270100421 | -1.497991065 | 0.134135572 | 0.494127397 |
| 0.253371456 | -1.497851323 | 0.134171883 | 0.494173157 |
| 0.16796602 | -1.497799543 | 0.13418534 | 0.494173157 |
| 0.292457143 | -1.497791729 | 0.134187371 | 0.494173157 |
| 0.610478653 | 1.497756173 | 0.134196611 | 0.494173157 |
| 0.448201072 | 1.497667046 | 0.134219778 | 0.494213704 |
| 0.076584683 | 1.497615599 | 0.134233152 | 0.494218191 |
| 0.266364662 | 1.497358734 | 0.13429994 | 0.494419318 |
| 0.983389225 | -1.497251533 | 0.134327821 | 0.494477188 |
| 0.61673974 | -1.497102349 | 0.134366629 | 0.494575266 |
| 1.44090261 | 1.49685478 | 0.134431049 | 0.494728248 |
| 0.199981648 | 1.496767534 | 0.134453757 | 0.494728248 |
| 0.177418969 | 1.496762703 | 0.134455014 | 0.494728248 |
| 0.084365664 | 1.4967556 | 0.134456863 | 0.494728248 |
| 1.39634876 | 1.496706774 | 0.134469573 | 0.494730241 |
| 1.876170488 | 1.496609168 | 0.134494983 | 0.494778957 |
| 0.088235521 | -1.496446239 | 0.134537408 | 0.494876797 |
| 0.121333563 | -1.496353561 | 0.134561544 | 0.494876797 |
| 0.315397907 | 1.496337614 | 0.134565698 | 0.494876797 |
| 0.345521966 | 1.496320077 | 0.134570266 | 0.494876797 |
| 0.282030596 | 1.496122973 | 0.134621612 | 0.49498855 |
| 0.306584968 | -1.496109958 | 0.134625003 | 0.49498855 |
| 1.402615642 | -1.496008541 | 0.134651429 | 0.495040945 |
| 0.649076361 | -1.495618534 | 0.13475309 | 0.495318357 |
| 0.343996928 | 1.495618234 | 0.134753169 | 0.495318357 |
| 0.681975349 | 1.495540696 | 0.134773387 | 0.495318357 |
| 0.567159226 | 1.49553215 | 0.134775616 | 0.495318357 |
| 1.829404306 | 1.495392818 | 0.134811954 | 0.495407124 |
| 0.226908074 | -1.495248958 | 0.134849481 | 0.495445451 |
| 0.133504911 | 1.49524165 | 0.134851387 | 0.495445451 |
| 0.665932446 | -1.495212698 | 0.134858941 | 0.495445451 |
| 0.297874372 | -1.494975553 | 0.134920823 | 0.495628009 |

| | | | |
|---|---|---|---|
| 1.871793504 | 1.49480783 | 0.134964602 | 0.495706294 |
| 1.039427036 | 1.494800493 | 0.134966518 | 0.495706294 |
| 0.143261597 | -1.494638121 | 0.135008911 | 0.495817209 |
| 0.419817153 | -1.494566482 | 0.135027619 | 0.495841126 |
| 0.511331782 | -1.494370239 | 0.135078876 | 0.495876533 |
| 0.27032591 | -1.49436828 | 0.135079387 | 0.495876533 |
| 0.329298359 | -1.494296691 | 0.13509809 | 0.495876533 |
| 0.110262374 | 1.494269384 | 0.135105224 | 0.495876533 |
| 0.426307659 | -1.494250513 | 0.135110154 | 0.495876533 |
| 0.422060248 | -1.494249423 | 0.135110439 | 0.495876533 |
| 0.460890641 | 1.494045426 | 0.135163746 | 0.496008122 |
| 1.103448614 | -1.494001846 | 0.135175137 | 0.496008122 |
| 0.210159656 | -1.493951568 | 0.135188279 | 0.496008122 |
| 0.527121981 | 1.493803441 | 0.135227002 | 0.496008122 |
| 0.527121981 | 1.493803441 | 0.135227002 | 0.496008122 |
| 0.527121981 | 1.493803441 | 0.135227002 | 0.496008122 |
| 0.265764132 | -1.493785511 | 0.13523169 | 0.496008122 |
| 0.105448917 | 1.493714807 | 0.135250177 | 0.496031182 |
| 2.423706729 | 1.49359143 | 0.135282441 | 0.49610476 |
| 0.049172685 | 1.493437105 | 0.135322806 | 0.496167195 |
| 1.017683606 | -1.493433028 | 0.135323873 | 0.496167195 |
| 0.406171006 | -1.493366106 | 0.13534138 | 0.496186639 |
| 0.452505112 | -1.493155384 | 0.135396518 | 0.496344029 |
| 0.200852986 | 1.49304824 | 0.13542456 | 0.49640207 |
| 0.697152041 | -1.492789339 | 0.135492339 | 0.496605744 |
| 1.915813191 | -1.492631188 | 0.135533755 | 0.496712764 |
| 0.31467828 | -1.492449137 | 0.135581442 | 0.496835184 |
| 0.320682041 | 1.492410369 | 0.135591598 | 0.496835184 |
| 0.270076163 | -1.49219372 | 0.135648368 | 0.496982767 |
| 0.404543159 | 1.492081986 | 0.135677654 | 0.496982767 |
| 0.254765744 | 1.492034199 | 0.13569018 | 0.496982767 |
| 1.225587322 | -1.492027771 | 0.135691865 | 0.496982767 |
| 1.032429119 | -1.492022601 | 0.13569322 | 0.496982767 |
| 0.418801998 | 1.491955608 | 0.135710783 | 0.496982767 |
| 0.183986215 | 1.491877562 | 0.135731246 | 0.496982767 |
| 0.478127785 | -1.491837827 | 0.135741665 | 0.496982767 |
| 0.130275531 | 1.491797649 | 0.1357522 | 0.496982767 |
| 0.170726049 | -1.491790367 | 0.13575411 | 0.496982767 |
| 1.071155256 | -1.491587166 | 0.135807405 | 0.497133111 |
| 2.416950986 | -1.491526048 | 0.135823438 | 0.497147041 |
| 0.443753089 | -1.491453912 | 0.135842363 | 0.497171553 |
| 0.214556757 | -1.49139662 | 0.135857395 | 0.497181815 |
| 0.604957307 | -1.491304262 | 0.13588163 | 0.497225752 |
| 0.965591544 | -1.491145661 | 0.135923256 | 0.497300411 |
| 0.130820472 | -1.49113332 | 0.135926496 | 0.497300411 |

| | | | |
|---|---|---|---|
| 0.863369586 | 1.490772191 | 0.136021315 | 0.497602541 |
| 0.651278064 | -1.49067193 | 0.136047649 | 0.4976541 |
| 0.211918352 | -1.490519001 | 0.136087824 | 0.497756276 |
| 0.72255416 | 1.490373804 | 0.136125976 | 0.497851034 |
| 0.1277376 | -1.490200699 | 0.136171473 | 0.497972633 |
| 0.461045496 | -1.489957205 | 0.136235489 | 0.498143092 |
| 0.285695733 | -1.489930204 | 0.136242589 | 0.498143092 |
| 2.408320421 | -1.489765366 | 0.136285941 | 0.498180512 |
| 0.649775511 | 1.489725685 | 0.136296378 | 0.498180512 |
| 1.951648615 | 1.489713237 | 0.136299653 | 0.498180512 |
| 0.152234896 | -1.48970494 | 0.136301835 | 0.498180512 |
| 0.466116395 | -1.489616244 | 0.136325168 | 0.498221006 |
| 0.945574752 | 1.489499746 | 0.13635582 | 0.498288238 |
| 0.618889854 | 1.489268594 | 0.136416654 | 0.498428271 |
| 0.240594973 | -1.489260982 | 0.136418658 | 0.498428271 |
| 0.889662491 | -1.489198978 | 0.13643498 | 0.498443114 |
| 0.144841328 | -1.489098366 | 0.136461468 | 0.498495092 |
| 0.900131966 | -1.488977257 | 0.136493358 | 0.498531458 |
| 0.224274366 | -1.488957145 | 0.136498654 | 0.498531458 |
| 0.139989739 | 1.488920866 | 0.136508208 | 0.498531458 |
| 0.103206119 | 1.48870543 | 0.136564955 | 0.498693903 |
| 0.415193401 | -1.488631978 | 0.136584306 | 0.498719777 |
| 0.554003703 | 1.488419773 | 0.136640225 | 0.498879155 |
| 0.344236407 | -1.488257774 | 0.136682926 | 0.498990251 |
| 0.194182213 | 1.488048473 | 0.136738111 | 0.499146895 |
| 0.117716789 | 1.487578973 | 0.136861962 | 0.499423759 |
| 0.145354455 | 1.487556786 | 0.136867817 | 0.499423759 |
| 1.1169066 | -1.487544578 | 0.136871039 | 0.499423759 |
| 0.407553606 | -1.487542028 | 0.136871712 | 0.499423759 |
| 0.6718339 | -1.48752658 | 0.136875788 | 0.499423759 |
| 0.166055849 | -1.487481608 | 0.136887657 | 0.499423759 |
| 0.943864909 | -1.48728832 | 0.136938678 | 0.499565076 |
| 0.476321098 | 1.486856822 | 0.13705263 | 0.499935927 |
| 1.150536775 | -1.486720764 | 0.137088576 | 0.499987751 |
| 0.183354524 | -1.486689349 | 0.137096877 | 0.499987751 |
| 0.903614925 | 1.486641678 | 0.137109474 | 0.499987751 |
| 0.186193151 | -1.48661688 | 0.137116027 | 0.499987751 |
| 1.233453419 | -1.486195871 | 0.137227319 | 0.500314353 |
| 0.315833232 | 1.486184959 | 0.137230205 | 0.500314353 |
| 0.386272187 | -1.485988834 | 0.137282074 | 0.500458584 |
| 1.480436077 | 1.485787958 | 0.137335216 | 0.500598949 |
| 0.091480294 | 1.485725911 | 0.137351634 | 0.500598949 |
| 3.114418029 | 1.485703684 | 0.137357516 | 0.500598949 |
| 0.300957471 | -1.485653829 | 0.137370709 | 0.500602159 |
| 0.44899328 | -1.48548117 | 0.137416408 | 0.500640104 |

| | | | |
|---|---|---|---|
| 0.440654825 | 1.485476012 | 0.137417773 | 0.500640104 |
| 0.253307369 | -1.485448181 | 0.137425141 | 0.500640104 |
| 0.464493564 | 1.485428407 | 0.137430375 | 0.500640104 |
| 0.297004803 | 1.485311444 | 0.137461342 | 0.500708048 |
| 0.303149516 | -1.485245375 | 0.137478836 | 0.500726913 |
| 2.397524182 | -1.485132657 | 0.137508687 | 0.500790773 |
| 0.137139151 | 1.484878666 | 0.137575968 | 0.500990929 |
| 1.909180473 | -1.484593678 | 0.137651491 | 0.501165432 |
| 0.239511884 | 1.484516233 | 0.13767202 | 0.501165432 |
| 0.186934407 | -1.484509194 | 0.137673886 | 0.501165432 |
| 0.438615423 | -1.484509126 | 0.137673904 | 0.501165432 |
| 0.574390858 | -1.484436566 | 0.13769314 | 0.501165432 |
| 0.524146262 | -1.484400717 | 0.137702645 | 0.501165432 |
| 0.181874759 | 1.484284125 | 0.13773356 | 0.501165432 |
| 0.453101534 | 1.484276206 | 0.13773566 | 0.501165432 |
| 0.325849986 | -1.484264115 | 0.137738867 | 0.501165432 |
| 0.466841571 | 1.484232872 | 0.137747152 | 0.501165432 |
| 0.292565756 | 1.484118692 | 0.137777435 | 0.501230759 |
| 0.652474832 | 1.484063074 | 0.137792188 | 0.501231196 |
| 0.097605752 | -1.48402529 | 0.137802211 | 0.501231196 |
| 0.556427215 | -1.483929848 | 0.137827532 | 0.501239765 |
| 0.2162228 | 1.483923474 | 0.137829224 | 0.501239765 |
| 0.277841659 | 1.483776031 | 0.137868348 | 0.501309154 |
| 0.185416653 | -1.483711352 | 0.137885513 | 0.501309154 |
| 0.255874388 | 1.483669109 | 0.137896725 | 0.501309154 |
| 0.257914875 | -1.483639637 | 0.137904548 | 0.501309154 |
| 0.46471276 | -1.483598012 | 0.137915597 | 0.501309154 |
| 0.164343901 | 1.483572824 | 0.137922283 | 0.501309154 |
| 0.529008135 | -1.483494221 | 0.137943151 | 0.501340183 |
| 0.262961073 | 1.48327992 | 0.138000055 | 0.501502167 |
| 0.464774258 | 1.482957727 | 0.138085643 | 0.501615871 |
| 0.184859572 | -1.482939897 | 0.13809038 | 0.501615871 |
| 0.286337899 | -1.482892583 | 0.138102952 | 0.501615871 |
| 0.23085317 | -1.482886205 | 0.138104647 | 0.501615871 |
| 1.061833896 | 1.482855472 | 0.138112814 | 0.501615871 |
| 0.996341492 | 1.48277434 | 0.138134376 | 0.501615871 |
| 0.996341492 | 1.48277434 | 0.138134376 | 0.501615871 |
| 0.996341492 | 1.48277434 | 0.138134376 | 0.501615871 |
| 0.126720118 | -1.482741949 | 0.138142985 | 0.501615871 |
| 0.208280959 | -1.482566371 | 0.138189657 | 0.501615871 |
| 0.645837628 | 1.482563195 | 0.138190502 | 0.501615871 |
| 0.426699578 | 1.482538159 | 0.138197158 | 0.501615871 |
| 0.443917345 | -1.482463515 | 0.138217005 | 0.501615871 |
| 0.163224525 | -1.48245525 | 0.138219202 | 0.501615871 |
| 1.042571014 | -1.482440933 | 0.138223009 | 0.501615871 |

| | | | |
|---|---|---|---|
| 0.463822494 | -1.482419372 | 0.138228743 | 0.501615871 |
| 0.626483604 | -1.482257519 | 0.138271787 | 0.501727293 |
| 0.212522235 | -1.482100332 | 0.1383136 | 0.501834229 |
| 0.150518505 | 1.481889788 | 0.138369623 | 0.501986213 |
| 1.905056991 | -1.481839948 | 0.138382887 | 0.501986213 |
| 0.296914122 | -1.481803718 | 0.138392529 | 0.501986213 |
| 0.105693225 | 1.481353488 | 0.138512402 | 0.502369544 |
| 1.126385926 | -1.481313992 | 0.138522922 | 0.502369544 |
| 0.3098622 | -1.481250286 | 0.138539891 | 0.502381091 |
| 0.164135421 | 1.481186574 | 0.138556863 | 0.502381091 |
| 0.115109319 | 1.481162882 | 0.138563175 | 0.502381091 |
| 0.504972357 | -1.48078374 | 0.138664211 | 0.502677115 |
| 0.610487462 | -1.480763714 | 0.138669549 | 0.502677115 |
| 0.356924101 | -1.480683404 | 0.138690958 | 0.502683397 |
| 0.366062169 | -1.480664458 | 0.138696009 | 0.502683397 |
| 0.077240535 | 1.480452168 | 0.138752617 | 0.502843737 |
| 0.335310947 | 1.480265713 | 0.13880235 | 0.502979138 |
| 0.087727268 | 1.479866301 | 0.138908931 | 0.503320497 |
| 0.504192825 | -1.47969482 | 0.138954709 | 0.503398602 |
| 1.819196749 | 1.479692796 | 0.138955249 | 0.503398602 |
| 0.274757288 | -1.47947199 | 0.139014212 | 0.503567341 |
| 0.104081288 | 1.479322419 | 0.139054164 | 0.503667188 |
| 0.504079368 | 1.479068694 | 0.139121956 | 0.503867851 |
| 0.139075394 | 1.478743587 | 0.139208858 | 0.504137683 |
| 0.557258378 | 1.478408829 | 0.139298384 | 0.504416965 |
| 0.155441872 | -1.478349283 | 0.139314313 | 0.504420305 |
| 0.618093436 | -1.478253827 | 0.139339851 | 0.504420305 |
| 0.130263829 | -1.478228627 | 0.139346594 | 0.504420305 |
| 0.845855785 | -1.478175296 | 0.139360864 | 0.504420305 |
| 0.075902931 | 1.478173525 | 0.139361338 | 0.504420305 |
| 0.860557508 | -1.477997936 | 0.139408331 | 0.504539254 |
| 0.489826906 | -1.477937444 | 0.139424523 | 0.504539254 |
| 0.172714964 | -1.477870595 | 0.139442418 | 0.504539254 |
| 0.087933877 | -1.477783024 | 0.139465864 | 0.504539254 |
| 0.079089099 | 1.477764031 | 0.139470949 | 0.504539254 |
| 0.220995003 | -1.477760919 | 0.139471782 | 0.504539254 |
| 0.255296083 | 1.477726244 | 0.139481067 | 0.504539254 |
| 0.508581987 | -1.477652025 | 0.139500942 | 0.504566256 |
| 0.106819003 | 1.477578242 | 0.139520702 | 0.504592839 |
| 1.068654946 | 1.477267156 | 0.139604038 | 0.504849327 |
| 0.283629543 | -1.477175834 | 0.13962851 | 0.504892916 |
| 0.556681623 | -1.477107755 | 0.139646755 | 0.504913986 |
| 0.214626567 | 1.477054995 | 0.139660896 | 0.504920213 |
| 1.446950235 | -1.476782219 | 0.139734024 | 0.505100047 |
| 0.168850526 | 1.476776773 | 0.139735485 | 0.505100047 |

| | | | |
|---:|---:|---:|---:|
| 0.601414741 | -1.476273742 | 0.13987042 | 0.505542852 |
| 0.108222029 | 1.476083866 | 0.13992138 | 0.505682085 |
| 0.594304103 | -1.476025388 | 0.139937077 | 0.505693865 |
| 0.236374861 | -1.475926231 | 0.139963697 | 0.50574479 |
| 0.443050578 | 1.475880232 | 0.139976047 | 0.50574479 |
| 0.174937282 | 1.475769255 | 0.140005847 | 0.505807511 |
| 0.097738005 | 1.475679922 | 0.140029838 | 0.505811857 |
| 0.241182316 | -1.47567213 | 0.140031931 | 0.505811857 |
| 0.327117519 | 1.475395402 | 0.140106271 | 0.50591802 |
| 1.255278527 | -1.475299101 | 0.140132148 | 0.50591802 |
| 1.255278527 | -1.475299101 | 0.140132148 | 0.50591802 |
| 1.255278527 | -1.475299101 | 0.140132148 | 0.50591802 |
| 1.255278527 | -1.475299101 | 0.140132148 | 0.50591802 |
| 0.454413186 | 1.475275125 | 0.140138591 | 0.50591802 |
| 0.52084191 | -1.475173784 | 0.140165828 | 0.50591802 |
| 0.215235521 | -1.475038992 | 0.140202061 | 0.50591802 |
| 2.452825853 | -1.475007075 | 0.140210641 | 0.50591802 |
| 2.452825853 | -1.475007075 | 0.140210641 | 0.50591802 |
| 2.452825853 | -1.475007075 | 0.140210641 | 0.50591802 |
| 2.452825853 | -1.475007075 | 0.140210641 | 0.50591802 |
| 0.297246071 | -1.474850106 | 0.140252847 | 0.505995893 |
| 0.337955751 | -1.474834241 | 0.140257113 | 0.505995893 |
| 0.249315737 | 1.47468724 | 0.140296648 | 0.506093614 |
| 0.094630504 | 1.474592761 | 0.140322062 | 0.506140384 |
| 0.319926487 | -1.474541116 | 0.140335956 | 0.506145595 |
| 0.235246822 | -1.474278828 | 0.140406533 | 0.506349295 |
| 0.508590855 | -1.474238667 | 0.140417342 | 0.506349295 |
| 0.145321374 | 1.474162764 | 0.140437773 | 0.506378057 |
| 0.37010431 | 1.4741059 | 0.14045308 | 0.506388342 |
| 0.172112024 | -1.47404314 | 0.140469976 | 0.506404353 |
| 0.236645433 | -1.473927187 | 0.140501197 | 0.506411051 |
| 0.894422895 | -1.47388435 | 0.140512732 | 0.506411051 |
| 0.556250193 | -1.473842287 | 0.14052406 | 0.506411051 |
| 0.217781813 | -1.473780346 | 0.140540742 | 0.506411051 |
| 0.270151064 | -1.473769969 | 0.140543536 | 0.506411051 |
| 0.362676015 | 1.47375872 | 0.140546567 | 0.506411051 |
| 0.540717844 | -1.473693332 | 0.140564179 | 0.506429631 |
| 0.13624786 | -1.473624826 | 0.140582633 | 0.506451241 |
| 0.107935436 | -1.473556591 | 0.140601016 | 0.50647259 |
| 0.163717124 | -1.473370131 | 0.14065126 | 0.50659586 |
| 0.125399637 | 1.473337117 | 0.140660157 | 0.50659586 |
| 0.382198282 | -1.473198733 | 0.140697457 | 0.506685314 |
| 0.726473559 | 1.47310558 | 0.140722569 | 0.506730867 |
| 0.088169336 | -1.472779084 | 0.140810614 | 0.506985925 |
| 0.264426509 | -1.472709234 | 0.140829456 | 0.506985925 |

| | | | |
|---|---|---|---|
| 0.09374243 | 1.472677334 | 0.140838061 | 0.506985925 |
| 0.078753753 | 1.472657994 | 0.140843279 | 0.506985925 |
| 0.286338437 | 1.472354159 | 0.140925265 | 0.507194292 |
| 0.102305978 | 1.472327877 | 0.140932359 | 0.507194292 |
| 0.382280328 | -1.472304799 | 0.140938588 | 0.507194292 |
| 0.233777389 | 1.472239116 | 0.140956318 | 0.507213202 |
| 2.386589972 | 1.472154213 | 0.140979239 | 0.507250786 |
| 0.233645755 | 1.47203993 | 0.141010095 | 0.507273489 |
| 0.217359633 | -1.472038425 | 0.141010501 | 0.507273489 |
| 1.495851546 | -1.47188952 | 0.141050714 | 0.507373258 |
| 0.248407547 | -1.471810404 | 0.141072083 | 0.507405234 |
| 0.228538404 | -1.471717781 | 0.141097104 | 0.507450336 |
| 0.263051285 | 1.471572869 | 0.141136257 | 0.507546251 |
| 1.066948308 | -1.471499791 | 0.141156004 | 0.507567467 |
| 0.345110855 | 1.471458645 | 0.141167124 | 0.507567467 |
| 0.124547051 | 1.471389718 | 0.141185752 | 0.507589559 |
| 0.525488911 | 1.471175006 | 0.141243795 | 0.507753333 |
| 1.008045698 | 1.471078976 | 0.14126976 | 0.507801777 |
| 0.168670448 | -1.47098995 | 0.141293835 | 0.507843417 |
| 0.201270385 | -1.470777724 | 0.141351239 | 0.507981348 |
| 0.713665117 | 1.470755694 | 0.141357198 | 0.507981348 |
| 0.719420118 | 1.470648422 | 0.141386221 | 0.508018867 |
| 1.055813493 | -1.470579102 | 0.141404979 | 0.508018867 |
| 0.457491966 | -1.470553479 | 0.141411913 | 0.508018867 |
| 0.835308203 | 1.470532395 | 0.141417619 | 0.508018867 |
| 1.460913308 | -1.470301076 | 0.14148023 | 0.508198885 |
| 0.355194874 | -1.470028397 | 0.141554063 | 0.508382578 |
| 1.474893591 | 1.470019854 | 0.141556377 | 0.508382578 |
| 1.393393457 | -1.469871622 | 0.141596527 | 0.508481856 |
| 0.17498522 | -1.469640801 | 0.141659064 | 0.508572505 |
| 0.484545245 | -1.469621636 | 0.141664257 | 0.508572505 |
| 0.472891189 | -1.46957976 | 0.141675605 | 0.508572505 |
| 0.131727293 | -1.469578358 | 0.141675985 | 0.508572505 |
| 0.355499394 | -1.469547633 | 0.141684312 | 0.508572505 |
| 0.229471299 | 1.469490198 | 0.141699879 | 0.50858348 |
| 0.574106944 | -1.469358916 | 0.141735465 | 0.5086663 |
| 0.128250267 | -1.469215032 | 0.141774474 | 0.508743729 |
| 0.09938855 | 1.469187039 | 0.141782065 | 0.508743729 |
| 0.28701868 | 1.468969104 | 0.141841169 | 0.50885514 |
| 0.291995592 | -1.468956808 | 0.141844505 | 0.50885514 |
| 1.093045515 | -1.468901399 | 0.141859535 | 0.50885514 |
| 0.299999651 | -1.468887977 | 0.141863176 | 0.50885514 |
| 0.692930296 | -1.468818866 | 0.141881926 | 0.508877499 |
| 0.638796732 | -1.468683414 | 0.141918678 | 0.508964419 |
| 0.41183176 | -1.468473256 | 0.141975716 | 0.509082087 |

| | | | |
|---|---|---|---|
| 2.383759615 | 1.468448559 | 0.14198242 | 0.509082087 |
| 0.43826174 | -1.468382933 | 0.142000235 | 0.509082087 |
| 0.477411162 | -1.468305224 | 0.142021333 | 0.509082087 |
| 0.185599127 | 1.468293435 | 0.142024534 | 0.509082087 |
| 0.24841211 | -1.468259861 | 0.142033649 | 0.509082087 |
| 0.353554675 | 1.468239655 | 0.142039136 | 0.509082087 |
| 0.363973876 | -1.468085602 | 0.142080972 | 0.509187145 |
| 0.072933581 | 1.467885922 | 0.142135213 | 0.509336637 |
| 0.734183753 | -1.467815702 | 0.142154291 | 0.50936011 |
| 0.121305195 | 1.467502717 | 0.142239351 | 0.509614518 |
| 0.418272442 | -1.467462215 | 0.142250361 | 0.509614518 |
| 0.53084485 | -1.467334978 | 0.142284953 | 0.509693535 |
| 0.273390958 | 1.467022837 | 0.142369843 | 0.509952699 |
| 0.562355124 | -1.466968762 | 0.142384553 | 0.509960462 |
| 0.469815094 | 1.466742859 | 0.142446019 | 0.510109222 |
| 2.402159911 | 1.466723892 | 0.142451181 | 0.510109222 |
| 0.989518818 | -1.466468483 | 0.142520701 | 0.51027504 |
| 0.194514957 | 1.466461555 | 0.142522587 | 0.51027504 |
| 0.466397837 | -1.466302869 | 0.142565794 | 0.510340119 |
| 0.559606155 | 1.466302597 | 0.142565868 | 0.510340119 |
| 0.243944858 | 1.465951727 | 0.142661438 | 0.510637271 |
| 0.134323087 | -1.465819156 | 0.142697561 | 0.510721605 |
| 0.101373215 | -1.465659295 | 0.142741129 | 0.510832569 |
| 0.319479649 | 1.46550881 | 0.142782151 | 0.51092853 |
| 1.060268806 | -1.465387429 | 0.142815245 | 0.51092853 |
| 0.725182996 | -1.465376609 | 0.142818195 | 0.51092853 |
| 0.382014436 | -1.465376559 | 0.142818209 | 0.51092853 |
| 0.499389459 | -1.465117288 | 0.142888921 | 0.511136524 |
| 0.458139008 | 1.46506527 | 0.142903111 | 0.511142314 |
| 0.188004671 | 1.465012467 | 0.142917516 | 0.511148873 |
| 0.155579469 | 1.464889629 | 0.142951033 | 0.511223775 |
| 1.138734202 | -1.464798967 | 0.142975774 | 0.511253173 |
| 0.094150513 | 1.464767351 | 0.142984402 | 0.511253173 |
| 0.16581812 | -1.464598773 | 0.143030417 | 0.511355688 |
| 0.453527929 | -1.464570164 | 0.143038227 | 0.511355688 |
| 1.469222128 | -1.46442284 | 0.143078451 | 0.511454517 |
| 0.548736885 | -1.464177672 | 0.143145409 | 0.511648883 |
| 0.142440559 | 1.464071869 | 0.143174313 | 0.51170423 |
| 2.623944298 | 1.464028853 | 0.143186065 | 0.51170423 |
| 0.200239301 | -1.463849151 | 0.14323517 | 0.511808442 |
| 0.191621866 | 1.463830005 | 0.143240402 | 0.511808442 |
| 0.298124455 | 1.463547028 | 0.143317755 | 0.512039833 |
| 0.101973479 | -1.463495153 | 0.143331939 | 0.512045512 |
| 0.550320188 | -1.463418454 | 0.143352912 | 0.512052081 |
| 2.455816838 | -1.463396317 | 0.143358966 | 0.512052081 |

| | | | |
|---|---|---|---|
| 0.408311574 | 1.463346921 | 0.143372475 | 0.512055348 |
| 0.374516755 | 1.463237768 | 0.14340233 | 0.512116989 |
| 0.105201822 | -1.463107123 | 0.143438069 | 0.512199633 |
| 0.119075608 | 1.462973727 | 0.143474568 | 0.512284974 |
| 0.79300631 | -1.462641039 | 0.143565628 | 0.512565094 |
| 0.620067514 | -1.462462427 | 0.143614533 | 0.51257687 |
| 1.731840238 | -1.462403348 | 0.143630713 | 0.51257687 |
| 0.497953556 | 1.462388393 | 0.143634808 | 0.51257687 |
| 0.581345031 | 1.462385395 | 0.143635629 | 0.51257687 |
| 0.262337305 | -1.462384466 | 0.143635884 | 0.51257687 |
| 1.11477394 | 1.462352757 | 0.143644568 | 0.51257687 |
| 0.390219642 | 1.462170851 | 0.143694397 | 0.512610647 |
| 0.253869201 | -1.462158595 | 0.143697755 | 0.512610647 |
| 0.467131072 | -1.46213247 | 0.143704913 | 0.512610647 |
| 0.591777368 | 1.462078694 | 0.143719647 | 0.512610647 |
| 1.916378007 | -1.462025741 | 0.143734156 | 0.512610647 |
| 0.521937162 | 1.461996784 | 0.143742091 | 0.512610647 |
| 0.525522489 | 1.461996062 | 0.143742289 | 0.512610647 |
| 0.135038584 | 1.461937509 | 0.143758335 | 0.512622907 |
| 1.437463509 | 1.461877657 | 0.143774739 | 0.51263644 |
| 0.282444114 | 1.461809121 | 0.143793524 | 0.512658462 |
| 0.474920268 | -1.461744551 | 0.143811224 | 0.51267661 |
| 0.463935873 | 1.461628861 | 0.143842941 | 0.512744722 |
| 0.574628096 | 1.46141482 | 0.143901636 | 0.512908979 |
| 0.3905034 | -1.46126848 | 0.143941776 | 0.513007077 |
| 0.13966093 | 1.461105046 | 0.143986616 | 0.513121906 |
| 0.156016668 | 1.46094326 | 0.144031013 | 0.513217875 |
| 0.152896243 | 1.460906435 | 0.14404112 | 0.513217875 |
| 0.883580042 | -1.460868933 | 0.144051414 | 0.513217875 |
| 0.122295997 | -1.460800484 | 0.144070203 | 0.513239841 |
| 0.394964064 | 1.46049945 | 0.144152859 | 0.513489305 |
| 0.166233354 | 1.460441787 | 0.144168695 | 0.513500729 |
| 0.131753573 | -1.460322513 | 0.144201457 | 0.51357243 |
| 0.132570787 | -1.460174911 | 0.144242009 | 0.513671857 |
| 0.208878179 | -1.460103716 | 0.144261571 | 0.513696529 |
| 0.167893942 | 1.460057568 | 0.144274253 | 0.513696697 |
| 0.158968341 | -1.459847589 | 0.144331966 | 0.513839461 |
| 0.717760998 | -1.459819728 | 0.144339625 | 0.513839461 |
| 1.922734841 | 1.459752271 | 0.14435817 | 0.513860487 |
| 0.548143312 | -1.459648808 | 0.144386618 | 0.513873049 |
| 0.440838673 | -1.459647502 | 0.144386977 | 0.513873049 |
| 0.287814342 | -1.45937394 | 0.144462214 | 0.514095818 |
| 0.20864877 | 1.459323477 | 0.144476097 | 0.514100222 |
| 0.3493817 | 1.459201355 | 0.144509696 | 0.514174781 |
| 0.216454408 | -1.459082038 | 0.144542529 | 0.514246601 |

| | | | |
|---|---|---|---|
| 0.158084785 | 1.458906281 | 0.144590904 | 0.514373697 |
| 0.311040509 | 1.458764421 | 0.144629958 | 0.514467616 |
| 0.658636898 | 1.458656832 | 0.144659583 | 0.514527979 |
| 0.104253558 | -1.458483108 | 0.144707428 | 0.514609906 |
| 0.164531427 | -1.458481281 | 0.144707931 | 0.514609906 |
| 0.322236143 | 1.458286198 | 0.144761673 | 0.514755999 |
| 0.403276418 | 1.458229286 | 0.144777354 | 0.514766739 |
| 0.166712368 | -1.458170999 | 0.144793415 | 0.514778829 |
| 0.641501395 | -1.458057747 | 0.144824626 | 0.514844773 |
| 0.124908059 | 1.457946144 | 0.144855388 | 0.514909107 |
| 0.990214712 | -1.457052928 | 0.145101771 | 0.515739819 |
| 0.369166006 | 1.456882359 | 0.145148856 | 0.515821914 |
| 1.00500938 | -1.456877342 | 0.145150241 | 0.515821914 |
| 0.613472407 | -1.456788323 | 0.14517482 | 0.51586417 |
| 0.707850096 | 1.456718727 | 0.145194038 | 0.515887372 |
| 0.342566452 | -1.456642128 | 0.145215192 | 0.515917449 |
| 0.610654972 | -1.456542863 | 0.14524261 | 0.515935934 |
| 1.010033519 | 1.456531405 | 0.145245775 | 0.515935934 |
| 0.651802515 | -1.456479451 | 0.145260126 | 0.515941837 |
| 0.179805894 | -1.456385128 | 0.145286184 | 0.515951431 |
| 0.628090179 | -1.456377807 | 0.145288207 | 0.515951431 |
| 0.339580192 | -1.45618672 | 0.14534101 | 0.51607475 |
| 0.45545833 | 1.456160272 | 0.145348319 | 0.51607475 |
| 0.32560017 | -1.456064073 | 0.145374908 | 0.516124084 |
| 0.562050404 | -1.455999732 | 0.145392694 | 0.516142158 |
| 0.568160128 | 1.455782166 | 0.145452847 | 0.516310622 |
| 0.383325818 | 1.455582771 | 0.145507994 | 0.516461284 |
| 0.283945784 | -1.455475872 | 0.145537565 | 0.51650092 |
| 0.194056951 | -1.455433719 | 0.145549227 | 0.51650092 |
| 0.888501171 | -1.455404645 | 0.145557271 | 0.51650092 |
| 0.196783898 | -1.455342539 | 0.145574456 | 0.516516818 |
| 0.317631032 | -1.455124642 | 0.145634758 | 0.516542046 |
| 0.888377308 | -1.45511874 | 0.145636392 | 0.516542046 |
| 0.525795752 | -1.455107046 | 0.145639629 | 0.516542046 |
| 0.832779932 | -1.455094046 | 0.145643227 | 0.516542046 |
| 0.518216756 | -1.455087322 | 0.145645089 | 0.516542046 |
| 0.568107885 | -1.454479697 | 0.145813359 | 0.517093723 |
| 0.600861706 | 1.454426549 | 0.145828084 | 0.51710084 |
| 1.051804174 | -1.454241357 | 0.145879403 | 0.517212272 |
| 0.184688896 | -1.45421407 | 0.145886965 | 0.517212272 |
| 0.22418342 | -1.454157922 | 0.145902528 | 0.517212272 |
| 0.402234302 | -1.454129547 | 0.145910393 | 0.517212272 |
| 0.497676556 | -1.453956306 | 0.145958421 | 0.517337413 |
| 0.279337206 | -1.453806481 | 0.145999966 | 0.517383676 |
| 0.152087356 | 1.45379891 | 0.146002066 | 0.517383676 |

| | | | |
|---|---|---|---|
| 0.165820432 | 1.453757339 | 0.146013595 | 0.517383676 |
| 0.255676679 | -1.453702207 | 0.146028886 | 0.517383676 |
| 0.203546234 | -1.453640188 | 0.146046089 | 0.517383676 |
| 1.540944165 | 1.45363393 | 0.146047825 | 0.517383676 |
| 0.234306089 | 1.453463092 | 0.14609522 | 0.517449935 |
| 0.436079509 | 1.453403482 | 0.14611176 | 0.517449935 |
| 0.39516037 | -1.453402433 | 0.146112051 | 0.517449935 |
| 0.675237897 | 1.453381774 | 0.146117784 | 0.517449935 |
| 0.222015373 | -1.453337167 | 0.146130163 | 0.517449935 |
| 0.312878991 | -1.453258215 | 0.146152074 | 0.517482455 |
| 0.295340742 | 1.453188744 | 0.146171357 | 0.517505661 |
| 0.580505119 | -1.453104696 | 0.146194687 | 0.517543196 |
| 1.092575703 | 1.452953441 | 0.146236682 | 0.517622397 |
| 2.422422459 | 1.452932406 | 0.146242522 | 0.517622397 |
| 1.526019011 | 1.452868241 | 0.14626034 | 0.5176404 |
| 0.123767868 | -1.452805142 | 0.146277864 | 0.517657358 |
| 0.308142956 | 1.452701552 | 0.146306636 | 0.517714117 |
| 0.241837108 | 1.452627807 | 0.146327121 | 0.517730079 |
| 0.292065568 | 1.452587638 | 0.146338281 | 0.517730079 |
| 0.404821332 | -1.452547801 | 0.146349348 | 0.517730079 |
| 0.093911662 | 1.452496798 | 0.146363519 | 0.517735162 |
| 0.277137914 | 1.452420538 | 0.146384709 | 0.517765072 |
| 0.074900026 | 1.452192219 | 0.146448166 | 0.51794446 |
| 0.143564083 | 1.451936563 | 0.146519245 | 0.518142004 |
| 0.136428313 | -1.451899655 | 0.146529509 | 0.518142004 |
| 0.73244263 | 1.451461167 | 0.146651488 | 0.518484284 |
| 0.365249289 | 1.451460012 | 0.146651809 | 0.518484284 |
| 0.110704288 | 1.451293858 | 0.146698051 | 0.51857371 |
| 1.350273743 | -1.45127747 | 0.146702612 | 0.51857371 |
| 1.847817159 | 1.451158321 | 0.14673578 | 0.51864586 |
| 1.012536539 | -1.451002675 | 0.146779115 | 0.518753936 |
| 0.347574955 | -1.4509546 | 0.146792503 | 0.518756156 |
| 0.221506861 | -1.450781501 | 0.146840712 | 0.518854214 |
| 1.035203056 | -1.450763333 | 0.146845773 | 0.518854214 |
| 0.221170918 | -1.450704901 | 0.14686205 | 0.518866635 |
| 0.632097887 | 1.450587962 | 0.146894629 | 0.518936644 |
| 0.420082299 | -1.45048984 | 0.14692197 | 0.518988139 |
| 0.154670528 | -1.450441837 | 0.146935347 | 0.518990301 |
| 0.106691114 | 1.450333464 | 0.146965552 | 0.519042081 |
| 0.27132425 | 1.450292904 | 0.146976857 | 0.519042081 |
| 0.547186804 | 1.450207695 | 0.14700061 | 0.519042081 |
| 0.746128326 | 1.450195202 | 0.147004093 | 0.519042081 |
| 1.253189432 | -1.450160248 | 0.147013837 | 0.519042081 |
| 0.657189474 | 1.449975293 | 0.147065409 | 0.519179075 |
| 0.644539069 | 1.449904766 | 0.147085078 | 0.51920343 |

| | | | |
|---|---|---|---|
| 0.53519428 | 1.449826286 | 0.147106967 | 0.519235617 |
| 0.508524668 | 1.449610601 | 0.147167138 | 0.51938283 |
| 0.089571815 | -1.449585208 | 0.147174223 | 0.51938283 |
| 2.494397006 | -1.449414485 | 0.147221866 | 0.519505869 |
| 0.081013059 | 1.449364752 | 0.147235747 | 0.519509763 |
| 1.274793429 | 1.449272504 | 0.147261497 | 0.519555531 |
| 0.405977692 | -1.449211977 | 0.147278394 | 0.51957006 |
| 0.304923805 | -1.449007498 | 0.147335489 | 0.519726383 |
| 0.165778229 | 1.448892492 | 0.147367608 | 0.519794588 |
| 0.721643036 | -1.448842966 | 0.147381442 | 0.519798288 |
| 0.274519948 | 1.448752768 | 0.147406638 | 0.519842059 |
| 0.237541131 | -1.4486711 | 0.147429455 | 0.519875239 |
| 0.423108139 | -1.448627561 | 0.14744162 | 0.519875239 |
| 0.312738686 | -1.448487567 | 0.147480741 | 0.519968084 |
| 0.238888915 | -1.448342294 | 0.147521345 | 0.520066144 |
| 0.168291157 | -1.448083177 | 0.14759379 | 0.520249142 |
| 0.151327633 | -1.44804689 | 0.147603937 | 0.520249142 |
| 0.220804832 | -1.448019343 | 0.147611641 | 0.520249142 |
| 0.165485923 | -1.447782944 | 0.147677764 | 0.520437076 |
| 0.191307359 | -1.447734369 | 0.147691354 | 0.520439857 |
| 1.030029451 | 1.447663197 | 0.147711267 | 0.52045491 |
| 0.99790023 | -1.447627602 | 0.147721227 | 0.52045491 |
| 0.78212889 | 1.447518107 | 0.147751869 | 0.520517761 |
| 0.092638716 | 1.447450276 | 0.147770853 | 0.520539539 |
| 0.995635513 | 1.447281849 | 0.147818001 | 0.520586726 |
| 1.012097609 | -1.447276089 | 0.147819613 | 0.520586726 |
| 0.30835149 | -1.447253788 | 0.147825857 | 0.520586726 |
| 0.230006813 | -1.44721947 | 0.147835465 | 0.520586726 |
| 1.044882092 | -1.447115743 | 0.14786451 | 0.52064391 |
| 0.213697322 | 1.446946094 | 0.147912022 | 0.520766105 |
| 0.13082646 | -1.44689738 | 0.147925667 | 0.520769051 |
| 0.511229875 | -1.446790085 | 0.147955724 | 0.52082977 |
| 0.162060522 | 1.446669589 | 0.147989486 | 0.520903515 |
| 0.533047393 | -1.446398889 | 0.148065353 | 0.521074433 |
| 1.022391552 | -1.446391658 | 0.14806738 | 0.521074433 |
| 0.11296155 | 1.446311187 | 0.148089939 | 0.521074433 |
| 0.365820411 | -1.446299839 | 0.148093121 | 0.521074433 |
| 1.520159844 | -1.446267728 | 0.148102124 | 0.521074433 |
| 0.06578986 | 1.446169653 | 0.148129623 | 0.52112609 |
| 0.354536185 | -1.446068689 | 0.148157937 | 0.521139929 |
| 0.216202688 | 1.446041801 | 0.148165478 | 0.521139929 |
| 0.14098595 | -1.446018511 | 0.14817201 | 0.521139929 |
| 0.340005278 | -1.445870633 | 0.14821349 | 0.52124073 |
| 0.177782147 | -1.44571204 | 0.148257986 | 0.521345597 |
| 0.380844677 | -1.445672953 | 0.148268954 | 0.521345597 |

| | | | |
|---|---|---|---|
| 0.243358502 | -1.445553575 | 0.148302456 | 0.521418303 |
| 0.863248331 | -1.445393986 | 0.148347252 | 0.521530701 |
| 0.091733919 | 1.445339485 | 0.148362552 | 0.521539396 |
| 0.280961945 | -1.445187468 | 0.148405236 | 0.521611712 |
| 0.929220071 | -1.445174836 | 0.148408783 | 0.521611712 |
| 0.080314258 | 1.445127471 | 0.148422084 | 0.521613372 |
| 0.421858638 | 1.445053457 | 0.148442871 | 0.521641334 |
| 0.177149403 | 1.44491945 | 0.148480512 | 0.521728517 |
| 0.47352778 | -1.444751014 | 0.148527835 | 0.521849699 |
| 0.570485256 | -1.444628106 | 0.148562374 | 0.521925948 |
| 0.599046719 | 1.444384521 | 0.148630843 | 0.522118155 |
| 0.152369695 | -1.44429725 | 0.148655379 | 0.522118155 |
| 0.662260883 | 1.444296431 | 0.148655609 | 0.522118155 |
| 0.088775249 | -1.444220846 | 0.148676863 | 0.522147697 |
| 0.414673778 | -1.443911076 | 0.148763991 | 0.522408562 |
| 0.263133231 | -1.443603866 | 0.148850437 | 0.522666989 |
| 0.132538682 | 1.443184004 | 0.148968644 | 0.523036886 |
| 0.299464376 | 1.443115748 | 0.148987868 | 0.523059212 |
| 0.591342512 | 1.442948354 | 0.14903502 | 0.523157576 |
| 1.426223369 | -1.442924927 | 0.14904162 | 0.523157576 |
| 0.108822036 | 1.442819701 | 0.149071268 | 0.523216472 |
| 2.417721238 | 1.442697688 | 0.149105651 | 0.523291977 |
| 0.124107161 | -1.442549021 | 0.149147553 | 0.523393856 |
| 0.439454571 | -1.442391982 | 0.149191825 | 0.52350403 |
| 0.204055077 | 1.442172075 | 0.149253836 | 0.523652581 |
| 0.446621066 | -1.442107887 | 0.14927194 | 0.523652581 |
| 0.353917555 | 1.442104847 | 0.149272798 | 0.523652581 |
| 0.382680193 | 1.442021138 | 0.149296411 | 0.523690231 |
| 0.228419749 | 1.441940721 | 0.149319097 | 0.523724625 |
| 0.050709392 | 1.441797762 | 0.149359434 | 0.523820917 |
| 0.079810457 | 1.441577055 | 0.149421725 | 0.52391237 |
| 0.092478897 | -1.441553847 | 0.149428276 | 0.52391237 |
| 0.646466455 | -1.441503907 | 0.149442374 | 0.52391237 |
| 0.205261879 | -1.441496675 | 0.149444416 | 0.52391237 |
| 0.232576542 | 1.441477108 | 0.14944994 | 0.52391237 |
| 0.31865412 | 1.441066881 | 0.149565789 | 0.524273287 |
| 0.691628659 | -1.440780618 | 0.149646671 | 0.524471 |
| 0.370886629 | -1.440760229 | 0.149652433 | 0.524471 |
| 0.438127336 | -1.440730297 | 0.149660892 | 0.524471 |
| 0.099991075 | 1.440677173 | 0.149675907 | 0.524478412 |
| 0.936291085 | -1.440540336 | 0.149714587 | 0.524568741 |
| 0.225330824 | -1.44040709 | 0.149752259 | 0.524655523 |
| 0.348694262 | -1.440319025 | 0.149777161 | 0.524697555 |
| 0.125247602 | 1.440241587 | 0.149799061 | 0.524729062 |
| 0.355954791 | -1.440123994 | 0.149832322 | 0.524800356 |

| | | | |
|---|---|---|---|
| 0.097999895 | -1.440038111 | 0.149856617 | 0.524819847 |
| 0.300372471 | 1.440013065 | 0.149863703 | 0.524819847 |
| 0.325654177 | -1.439898145 | 0.149896218 | 0.524888505 |
| 0.332389169 | -1.439694023 | 0.149953985 | 0.525045568 |
| 0.227002002 | 1.43953846 | 0.149998021 | 0.525154529 |
| 0.263247818 | -1.439433914 | 0.150027621 | 0.525212935 |
| 0.347344305 | 1.43925143 | 0.150079298 | 0.525348611 |
| 0.329086145 | 1.439162646 | 0.150104446 | 0.525391405 |
| 0.986723872 | -1.439005017 | 0.150149101 | 0.525489467 |
| 0.497069228 | 1.438878399 | 0.150184979 | 0.525489467 |
| 0.648232904 | -1.438866181 | 0.150188441 | 0.525489467 |
| 0.384562801 | 1.438861476 | 0.150189774 | 0.525489467 |
| 0.143865494 | 1.438752035 | 0.150220791 | 0.525489467 |
| 0.364201176 | 1.438748724 | 0.150221729 | 0.525489467 |
| 0.231194246 | 1.43874447 | 0.150222935 | 0.525489467 |
| 0.110003452 | 1.438672764 | 0.150243259 | 0.525515351 |
| 0.19064112 | 1.438483069 | 0.150297038 | 0.525644764 |
| 0.517634757 | 1.438428635 | 0.150312473 | 0.525644764 |
| 0.293170716 | -1.438405463 | 0.150319044 | 0.525644764 |
| 0.428589293 | 1.438144463 | 0.150393069 | 0.525858394 |
| 0.299937455 | -1.438081089 | 0.150411048 | 0.525875524 |
| 0.612954656 | -1.438036012 | 0.150423836 | 0.525875524 |
| 0.506078737 | 1.437882935 | 0.150467272 | 0.525982148 |
| 0.385256444 | 1.437821767 | 0.150484632 | 0.525984233 |
| 0.45385833 | -1.437720935 | 0.150513251 | 0.525984233 |
| 0.553713742 | -1.437688328 | 0.150522506 | 0.525984233 |
| 0.195580493 | -1.437626498 | 0.150540058 | 0.525984233 |
| 0.219837006 | -1.437606352 | 0.150545778 | 0.525984233 |
| 0.156995112 | -1.43756337 | 0.15055798 | 0.525984233 |
| 0.377076247 | -1.437561799 | 0.150558426 | 0.525984233 |
| 0.291570303 | -1.437436439 | 0.150594021 | 0.526063383 |
| 0.502753883 | 1.437371945 | 0.150612336 | 0.526082161 |
| 0.125370187 | 1.437214453 | 0.150657067 | 0.5261932 |
| 0.294012251 | -1.43715933 | 0.150672726 | 0.526202689 |
| 0.937321153 | -1.437053072 | 0.150702914 | 0.526262912 |
| 0.190166239 | -1.436947498 | 0.150732912 | 0.526322462 |
| 0.552593469 | -1.436875196 | 0.150753459 | 0.526349003 |
| 0.170062208 | 1.436818879 | 0.150769465 | 0.526359685 |
| 0.363509714 | -1.436576476 | 0.150838372 | 0.526555037 |
| 0.54194916 | 1.436462828 | 0.150870686 | 0.526612912 |
| 0.268570635 | -1.436427069 | 0.150880855 | 0.526612912 |
| 0.246850223 | 1.436257962 | 0.150928951 | 0.526735562 |
| 1.118708714 | 1.436135687 | 0.150963735 | 0.526801499 |
| 1.8659757 | 1.436100456 | 0.150973758 | 0.526801499 |
| 0.28433171 | -1.435690354 | 0.151090471 | 0.527163509 |

| | | | |
|---|---|---|---|
| 0.106518516 | 1.435608149 | 0.151113875 | 0.527199924 |
| 1.292884786 | -1.435316562 | 0.15119691 | 0.52741246 |
| 0.120707344 | 1.435303122 | 0.151200739 | 0.52741246 |
| 0.76601366 | 1.435187728 | 0.15123361 | 0.527481866 |
| 0.480135276 | -1.435109959 | 0.151255766 | 0.527513891 |
| 0.600312033 | 1.435042348 | 0.15127503 | 0.527535825 |
| 1.094924436 | 1.434982059 | 0.15129221 | 0.527550487 |
| 2.404382521 | -1.434899046 | 0.151315868 | 0.52755498 |
| 0.677732237 | 1.434886478 | 0.151319449 | 0.52755498 |
| 0.231137332 | -1.434819501 | 0.151338539 | 0.527576296 |
| 0.207603728 | 1.434711965 | 0.151369193 | 0.52760994 |
| 0.506141027 | 1.434694598 | 0.151374144 | 0.52760994 |
| 0.45245598 | -1.434555722 | 0.15141374 | 0.527702711 |
| 0.69434983 | -1.434406207 | 0.151456378 | 0.527806068 |
| 1.080712773 | -1.433794488 | 0.151630918 | 0.528300078 |
| 0.082704399 | -1.433781913 | 0.151634508 | 0.528300078 |
| 0.494539167 | -1.433761267 | 0.151640402 | 0.528300078 |
| 0.158570885 | -1.433718044 | 0.151652741 | 0.528300078 |
| 0.20394305 | 1.433573408 | 0.151694037 | 0.528300078 |
| 0.458139025 | -1.433561208 | 0.15169752 | 0.528300078 |
| 0.22140864 | 1.433539673 | 0.15170367 | 0.528300078 |
| 0.527535298 | -1.433523857 | 0.151708186 | 0.528300078 |
| 0.849876318 | -1.433499717 | 0.15171508 | 0.528300078 |
| 0.113521615 | 1.433416349 | 0.151738889 | 0.52830765 |
| 1.008991268 | 1.433401108 | 0.151743242 | 0.52830765 |
| 0.187878464 | 1.433234854 | 0.151790732 | 0.528427741 |
| 0.578775621 | -1.43317731 | 0.151807172 | 0.528439727 |
| 3.065104346 | 1.433124877 | 0.151822153 | 0.528446632 |
| 0.155592342 | -1.43292536 | 0.151879169 | 0.528599834 |
| 1.033097783 | 1.432659511 | 0.151955166 | 0.528782612 |
| 2.393172196 | -1.432650659 | 0.151957697 | 0.528782612 |
| 0.158739616 | 1.432535708 | 0.151990566 | 0.528851729 |
| 0.495815378 | -1.43203885 | 0.152132703 | 0.529300996 |
| 0.810174396 | -1.431786519 | 0.152204927 | 0.529506965 |
| 0.898338033 | 1.431656288 | 0.152242212 | 0.529591364 |
| 0.18818613 | -1.431556773 | 0.152270708 | 0.529645175 |
| 0.140341847 | -1.431435489 | 0.152305443 | 0.529700592 |
| 0.19543541 | -1.43136321 | 0.152326147 | 0.529700592 |
| 0.093289157 | 1.431338968 | 0.152333091 | 0.529700592 |
| 0.199341863 | -1.431207148 | 0.152370856 | 0.529700592 |
| 0.266310553 | 1.431179173 | 0.152378871 | 0.529700592 |
| 1.207674336 | -1.431178095 | 0.15237918 | 0.529700592 |
| 0.185436011 | 1.431159078 | 0.152384629 | 0.529700592 |
| 0.248934149 | 1.431137311 | 0.152390866 | 0.529700592 |
| 1.047447298 | -1.430956073 | 0.152442805 | 0.529788856 |

| | | | |
|---|---|---|---|
| 0.109426137 | 1.430941648 | 0.15244694 | 0.529788856 |
| 0.672506033 | -1.430871109 | 0.152467159 | 0.529788856 |
| 0.328120892 | -1.430866847 | 0.15246838 | 0.529788856 |
| 0.522951276 | -1.430742277 | 0.152504092 | 0.52986766 |
| 0.621994538 | 1.43068465 | 0.152520614 | 0.529879786 |
| 0.575329388 | -1.430635744 | 0.152534638 | 0.529883228 |
| 0.094796605 | -1.430417056 | 0.152597356 | 0.530055814 |
| 0.555350681 | -1.430248151 | 0.15264581 | 0.530178827 |
| 0.257279054 | 1.430078908 | 0.152694373 | 0.530270962 |
| 0.120525985 | -1.430064801 | 0.152698422 | 0.530270962 |
| 0.280367272 | -1.429819051 | 0.15276896 | 0.530451816 |
| 0.121803861 | -1.429792459 | 0.152776594 | 0.530451816 |
| 0.227915216 | -1.429702917 | 0.152802303 | 0.530495775 |
| 0.284477592 | -1.429405604 | 0.152887689 | 0.530746896 |
| 0.34272421 | 1.429300607 | 0.152917852 | 0.530806285 |
| 0.953349574 | -1.429138365 | 0.152964469 | 0.530895376 |
| 0.292866621 | 1.429120394 | 0.152969633 | 0.530895376 |
| 0.104646324 | 1.428991089 | 0.153006795 | 0.530938501 |
| 0.158437353 | 1.428966896 | 0.153013748 | 0.530938501 |
| 0.619582633 | 1.428940851 | 0.153021235 | 0.530938501 |
| 0.118333384 | 1.42884201 | 0.153049648 | 0.530991773 |
| 0.171569186 | -1.428677382 | 0.153096982 | 0.531068717 |
| 0.148977768 | 1.428674016 | 0.15309795 | 0.531068717 |
| 0.840986401 | -1.428549418 | 0.153133781 | 0.531147695 |
| 0.574491041 | 1.428463127 | 0.1531586 | 0.531162724 |
| 0.623274961 | 1.428443513 | 0.153164242 | 0.531162724 |
| 0.594607196 | 1.428311842 | 0.153202121 | 0.531190061 |
| 0.090589642 | 1.428287372 | 0.153209161 | 0.531190061 |
| 1.124563932 | -1.428279869 | 0.15321132 | 0.531190061 |
| 0.660950069 | -1.42800688 | 0.153289878 | 0.531351191 |
| 1.88746826 | 1.427990748 | 0.153294521 | 0.531351191 |
| 0.216298618 | -1.427950132 | 0.153306212 | 0.531351191 |
| 0.357354784 | 1.427936732 | 0.15331007 | 0.531351191 |
| 0.308844444 | -1.427713923 | 0.153374217 | 0.531483283 |
| 1.936890978 | -1.427713544 | 0.153374326 | 0.531483283 |
| 0.262836066 | 1.427579881 | 0.153412818 | 0.531563193 |
| 1.10667508 | 1.427542671 | 0.153423535 | 0.531563193 |
| 0.074574467 | 1.427437557 | 0.153453812 | 0.531580866 |
| 1.161551314 | -1.42743418 | 0.153454784 | 0.531580866 |
| 0.067212952 | 1.427130547 | 0.153542269 | 0.531838607 |
| 0.150029627 | -1.427003862 | 0.153578781 | 0.531919763 |
| 0.280713881 | -1.42687275 | 0.153616577 | 0.531996547 |
| 0.855435958 | -1.426821441 | 0.153631369 | 0.531996547 |
| 0.574204857 | 1.42677263 | 0.153645443 | 0.531996547 |
| 0.543624791 | 1.426711217 | 0.153663151 | 0.531996547 |

| | | | |
| --- | --- | --- | --- |
| 0.396157714 | 1.42670004 | 0.153666374 | 0.531996547 |
| 0.335338162 | -1.426559593 | 0.153706878 | 0.532091465 |
| 0.141919785 | -1.426440796 | 0.153741145 | 0.532163253 |
| 0.610540572 | -1.426367825 | 0.153762196 | 0.532163253 |
| 0.460538204 | -1.426306571 | 0.153779869 | 0.532163253 |
| 0.401279472 | 1.426306216 | 0.153779971 | 0.532163253 |
| 0.50152355 | 1.426210355 | 0.153807632 | 0.532213675 |
| 0.55303614 | -1.425956807 | 0.15388081 | 0.53242158 |
| 0.540048131 | 1.425774921 | 0.153933322 | 0.532557949 |
| 1.016599861 | 1.425636815 | 0.153973204 | 0.532578521 |
| 0.494564127 | -1.425630719 | 0.153974964 | 0.532578521 |
| 0.120568672 | -1.42561825 | 0.153978566 | 0.532578521 |
| 1.054206359 | 1.425455265 | 0.154025643 | 0.532696034 |
| 0.918674408 | -1.42526432 | 0.15408081 | 0.532841505 |
| 0.489313421 | 1.425069572 | 0.154137091 | 0.532990803 |
| 0.267554732 | -1.424955859 | 0.154169961 | 0.533059127 |
| 0.122828155 | -1.424888302 | 0.154189492 | 0.533081323 |
| 0.37214515 | 1.424797912 | 0.154215626 | 0.533116348 |
| 0.192622228 | -1.424739788 | 0.154232433 | 0.533116348 |
| 1.541246445 | 1.424620413 | 0.154266956 | 0.533116348 |
| 0.745461716 | 1.424603583 | 0.154271824 | 0.533116348 |
| 0.516042218 | -1.424536099 | 0.154291343 | 0.533116348 |
| 0.25967723 | -1.424527784 | 0.154293748 | 0.533116348 |
| 0.547249243 | 1.424522326 | 0.154295327 | 0.533116348 |
| 0.633725033 | 1.424468071 | 0.154311021 | 0.533116348 |
| 0.598962241 | -1.424445218 | 0.154317633 | 0.533116348 |
| 0.121847917 | 1.424043675 | 0.154433829 | 0.533472442 |
| 0.323945016 | 1.42397522 | 0.154453645 | 0.533495567 |
| 1.933845131 | -1.423735749 | 0.154522981 | 0.533689718 |
| 0.210623566 | -1.42360909 | 0.154559663 | 0.533771067 |
| 0.308717347 | -1.423557843 | 0.154574507 | 0.533776991 |
| 2.454606503 | -1.423486901 | 0.154595057 | 0.533802617 |
| 0.094769458 | 1.423299496 | 0.154649353 | 0.533919185 |
| 0.399995791 | -1.423279732 | 0.15465508 | 0.533919185 |
| 0.538118151 | -1.423145121 | 0.154694091 | 0.533970401 |
| 0.261153789 | 1.423137906 | 0.154696182 | 0.533970401 |
| 1.289020413 | 1.42299983 | 0.154736205 | 0.53405333 |
| 0.980531939 | 1.422964394 | 0.154746477 | 0.53405333 |
| 0.714555811 | -1.422715169 | 0.154818741 | 0.534257375 |
| 0.319841263 | 1.422600378 | 0.154852034 | 0.534326913 |
| 0.742093133 | -1.422554079 | 0.154865464 | 0.534327906 |
| 1.374894895 | -1.422412001 | 0.154906681 | 0.53440288 |
| 1.40727247 | -1.42234808 | 0.154925228 | 0.53440288 |
| 0.099389112 | 1.422343262 | 0.154926626 | 0.53440288 |
| 0.384752221 | 1.422240199 | 0.154956532 | 0.534434296 |

| | | | |
| --- | --- | --- | --- |
| 0.420605258 | -1.422206458 | 0.154966324 | 0.534434296 |
| 0.79256395 | -1.422175989 | 0.154975167 | 0.534434296 |
| 0.531806467 | 1.42212837 | 0.154988988 | 0.534436629 |
| 0.225821206 | 1.42198942 | 0.155029322 | 0.534493989 |
| 0.596812075 | -1.421980488 | 0.155031915 | 0.534493989 |
| 1.92942637 | 1.421838102 | 0.155073256 | 0.534560997 |
| 0.456314482 | 1.421815559 | 0.155079802 | 0.534560997 |
| 0.350404236 | 1.421777703 | 0.155090795 | 0.534560997 |
| 0.190207843 | 1.421690935 | 0.155115993 | 0.534602529 |
| 0.251710412 | -1.42146593 | 0.155181351 | 0.534782453 |
| 0.126688475 | -1.421239322 | 0.155247197 | 0.534929046 |
| 0.135476596 | -1.421228978 | 0.155250203 | 0.534929046 |
| 2.371661361 | -1.421102852 | 0.155286861 | 0.534980037 |
| 1.48153416 | -1.421087519 | 0.155291318 | 0.534980037 |
| 0.947956313 | -1.420761699 | 0.155386049 | 0.535228991 |
| 0.684010266 | 1.420748418 | 0.155389911 | 0.535228991 |
| 0.355994955 | -1.420475704 | 0.155469237 | 0.535456861 |
| 0.26188689 | 1.420415539 | 0.155486741 | 0.535471789 |
| 0.629896499 | 1.420353932 | 0.155504667 | 0.535488165 |
| 0.652959409 | -1.419827503 | 0.155657906 | 0.535970455 |
| 0.611106029 | 1.419225676 | 0.155833233 | 0.536528713 |
| 0.400852018 | -1.41887886 | 0.155934337 | 0.536778142 |
| 0.276635791 | -1.418877228 | 0.155934812 | 0.536778142 |
| 0.457023685 | -1.418814499 | 0.155953104 | 0.536778142 |
| 0.244545012 | -1.418763195 | 0.155968066 | 0.536778142 |
| 0.316128728 | 1.41875077 | 0.15597169 | 0.536778142 |
| 1.803594052 | 1.418632718 | 0.156006122 | 0.536851199 |
| 0.294940352 | 1.418208654 | 0.156129856 | 0.537150879 |
| 0.376836187 | -1.418208646 | 0.156129858 | 0.537150879 |
| 0.266705983 | -1.41817273 | 0.156140341 | 0.537150879 |
| 0.562063071 | 1.418122092 | 0.156155122 | 0.537150879 |
| 1.978484721 | 1.418107901 | 0.156159265 | 0.537150879 |
| 0.065682905 | 1.418038203 | 0.156179611 | 0.53717542 |
| 0.569133011 | -1.417909087 | 0.156217309 | 0.53725963 |
| 0.100445671 | 1.417844518 | 0.156236164 | 0.537279027 |
| 0.966336928 | -1.417454741 | 0.156350018 | 0.537585327 |
| 0.126989573 | 1.417449062 | 0.156351677 | 0.537585327 |
| 3.163558297 | -1.416932607 | 0.156502632 | 0.53802219 |
| 0.250524762 | 1.416923823 | 0.156505201 | 0.53802219 |
| 0.349768126 | 1.416865693 | 0.156522199 | 0.538025752 |
| 0.122104705 | -1.416829774 | 0.156532703 | 0.538025752 |
| 2.463595779 | -1.416541558 | 0.156617006 | 0.53826455 |
| 0.386395972 | 1.416458709 | 0.156641245 | 0.53826455 |
| 0.378847528 | 1.416422154 | 0.156651941 | 0.53826455 |
| 0.223687431 | -1.416410797 | 0.156655264 | 0.53826455 |

| | | | |
|---|---|---|---|
| 0.212713023 | 1.416354249 | 0.156671812 | 0.53826455 |
| 1.362427072 | 1.416301059 | 0.156687378 | 0.53826455 |
| 0.227271987 | -1.416232807 | 0.156707354 | 0.53826455 |
| 0.380698684 | -1.416198629 | 0.156717357 | 0.53826455 |
| 0.235361797 | 1.416185064 | 0.156721328 | 0.53826455 |
| 1.140569097 | -1.416011634 | 0.156772098 | 0.538393443 |
| 0.288525449 | 1.41580332 | 0.156833097 | 0.538557439 |
| 0.138588858 | 1.415701868 | 0.156862811 | 0.538613983 |
| 0.618881885 | 1.415622393 | 0.156886091 | 0.538648429 |
| 0.089922173 | 1.415513071 | 0.156918119 | 0.538712899 |
| 0.148398805 | -1.415449419 | 0.156936769 | 0.538731437 |
| 0.175006927 | -1.415321877 | 0.156974144 | 0.538781632 |
| 0.162227335 | -1.41530908 | 0.156977894 | 0.538781632 |
| 0.318069315 | 1.415161509 | 0.157021147 | 0.538884596 |
| 0.267261872 | -1.415106109 | 0.157037387 | 0.538894842 |
| 0.664632741 | -1.414972693 | 0.157076503 | 0.538911921 |
| 0.570645095 | 1.414938946 | 0.157086398 | 0.538911921 |
| 0.237697997 | -1.414912446 | 0.157094168 | 0.538911921 |
| 0.231829304 | 1.414908303 | 0.157095383 | 0.538911921 |
| 0.990912597 | -1.41473954 | 0.157144877 | 0.539003588 |
| 0.278520056 | 1.414726783 | 0.157148618 | 0.539003588 |
| 0.281876591 | 1.414536583 | 0.157204414 | 0.539149478 |
| 0.23990578 | 1.414393184 | 0.15724649 | 0.539185743 |
| 0.569563872 | -1.414380371 | 0.15725025 | 0.539185743 |
| 0.095812454 | 1.414364961 | 0.157254773 | 0.539185743 |
| 1.057771035 | 1.414216007 | 0.15729849 | 0.539290158 |
| 0.176509547 | -1.414056092 | 0.157345434 | 0.53940562 |
| 0.534151894 | 1.41397397 | 0.157369545 | 0.539442794 |
| 0.168760279 | -1.413852541 | 0.157405203 | 0.539519537 |
| 0.263263949 | 1.413769662 | 0.157429544 | 0.539557481 |
| 0.771235422 | 1.413695461 | 0.157451339 | 0.539586693 |
| 0.34371208 | -1.413520999 | 0.157502592 | 0.539716845 |
| 1.318727106 | 1.413355125 | 0.157551333 | 0.539838371 |
| 0.237261147 | 1.413133521 | 0.157616469 | 0.5399824 |
| 0.673561776 | 1.413086611 | 0.15763026 | 0.5399824 |
| 0.310517194 | -1.413076571 | 0.157633211 | 0.5399824 |
| 0.224122635 | -1.412987105 | 0.157659516 | 0.540025362 |
| 0.094729626 | -1.412943569 | 0.157672317 | 0.540025362 |
| 0.347069373 | 1.412889676 | 0.157688165 | 0.540034149 |
| 0.607482436 | -1.412811492 | 0.157711158 | 0.540067403 |
| 1.515536312 | -1.412673107 | 0.157751863 | 0.540089055 |
| 0.353267375 | -1.412631898 | 0.157763985 | 0.540089055 |
| 0.126586601 | -1.412614957 | 0.157768969 | 0.540089055 |
| 0.474381603 | 1.412609358 | 0.157770616 | 0.540089055 |
| 0.282879961 | -1.412395931 | 0.157833414 | 0.540258541 |

| | | | |
|---|---|---|---|
| 0.246522636 | 1.412254277 | 0.157875104 | 0.540355752 |
| 0.170219035 | -1.412199638 | 0.157891187 | 0.54036531 |
| 0.223699153 | 1.412129531 | 0.157911825 | 0.540390453 |
| 0.163610213 | -1.411933835 | 0.157969444 | 0.540542135 |
| 0.135653392 | 1.411625417 | 0.158060285 | 0.54080746 |
| 0.353194492 | -1.411266968 | 0.15816591 | 0.541123324 |
| 1.49640908 | 1.410761811 | 0.158314859 | 0.541587339 |
| 0.380364149 | 1.410333693 | 0.158441174 | 0.541945787 |
| 0.151639186 | -1.41027227 | 0.158459303 | 0.541945787 |
| 0.287610642 | -1.410271173 | 0.158459627 | 0.541945787 |
| 2.41292351 | -1.410195663 | 0.158481916 | 0.541976427 |
| 0.470476947 | -1.410132944 | 0.158500431 | 0.541994158 |
| 0.387992142 | -1.410029287 | 0.158531035 | 0.542053219 |
| 0.275683307 | -1.409868839 | 0.158578415 | 0.542122707 |
| 0.455806071 | -1.40981996 | 0.158592851 | 0.542122707 |
| 0.339192016 | -1.40975533 | 0.158611941 | 0.542122707 |
| 0.629893832 | 1.409750656 | 0.158613321 | 0.542122707 |
| 0.054771498 | 1.409732005 | 0.158618831 | 0.542122707 |
| 1.887184624 | 1.409689589 | 0.15863136 | 0.542122707 |
| 0.775042346 | -1.409582904 | 0.158662878 | 0.542156044 |
| 0.429214237 | -1.409522081 | 0.158680849 | 0.542156044 |
| 0.309032825 | 1.409521168 | 0.158681119 | 0.542156044 |
| 1.379674154 | -1.409446806 | 0.158703092 | 0.542185558 |
| 0.15132657 | -1.409282536 | 0.158751641 | 0.542244909 |
| 0.094813408 | 1.409254717 | 0.158759864 | 0.542244909 |
| 1.391475018 | 1.409252648 | 0.158760475 | 0.542244909 |
| 0.170368068 | 1.409087219 | 0.15880938 | 0.54236638 |
| 1.846629628 | 1.408988641 | 0.158838527 | 0.542420362 |
| 0.262009292 | -1.408843605 | 0.158881418 | 0.542521265 |
| 0.78329807 | -1.408678419 | 0.158930279 | 0.542642534 |
| 0.179187104 | -1.40846671 | 0.158992918 | 0.542705511 |
| 0.259029608 | 1.408452811 | 0.158997031 | 0.542705511 |
| 0.52800416 | 1.40844549 | 0.158999197 | 0.542705511 |
| 0.182472411 | 1.408359106 | 0.159024762 | 0.542705511 |
| 0.154043975 | 1.408321738 | 0.159035822 | 0.542705511 |
| 0.324547799 | -1.408312915 | 0.159038433 | 0.542705511 |
| 0.099817684 | 1.408300322 | 0.15904216 | 0.542705511 |
| 1.080962352 | -1.408131873 | 0.159092025 | 0.54279308 |
| 0.463037332 | -1.408123433 | 0.159094523 | 0.54279308 |
| 0.548353564 | 1.408016895 | 0.159126067 | 0.542831512 |
| 0.356465018 | 1.407995203 | 0.15913249 | 0.542831512 |
| 0.631771133 | 1.407919628 | 0.15915487 | 0.54285057 |
| 0.416605877 | 1.407886164 | 0.159164781 | 0.54285057 |
| 0.759445218 | -1.407775619 | 0.159197522 | 0.5428724 |
| 1.202026676 | 1.407774392 | 0.159197885 | 0.5428724 |

| | | | |
|---|---|---|---|
| 0.427151955 | 1.407682052 | 0.159225239 | 0.54289985 |
| 0.312022273 | -1.407657066 | 0.159232641 | 0.54289985 |
| 0.675884042 | -1.407544339 | 0.159266039 | 0.542968188 |
| 0.143331479 | 1.407465221 | 0.159289483 | 0.543002582 |
| 0.185400855 | -1.407130462 | 0.159388707 | 0.543257564 |
| 0.333551464 | -1.40712271 | 0.159391005 | 0.543257564 |
| 0.622980772 | 1.406726818 | 0.15950841 | 0.543602703 |
| 0.283266552 | 1.406691091 | 0.159519009 | 0.543602703 |
| 0.370488353 | 1.406501815 | 0.159575166 | 0.543678208 |
| 0.305278219 | -1.406500356 | 0.159575599 | 0.543678208 |
| 0.24798705 | -1.406467761 | 0.159585271 | 0.543678208 |
| 0.428795642 | -1.40640242 | 0.159604662 | 0.543678208 |
| 0.353896537 | 1.406391088 | 0.159608025 | 0.543678208 |
| 0.193398504 | -1.406315374 | 0.159630497 | 0.543709202 |
| 0.532221835 | 1.406230998 | 0.159655542 | 0.543748956 |
| 0.209046508 | -1.406075135 | 0.159701815 | 0.543822158 |
| 0.452149495 | 1.406068494 | 0.159703787 | 0.543822158 |
| 0.20905975 | -1.405983354 | 0.159729068 | 0.543830134 |
| 0.539118535 | -1.405970514 | 0.159732881 | 0.543830134 |
| 0.373276944 | -1.405902018 | 0.159753222 | 0.543853847 |
| 0.151341203 | 1.405797459 | 0.159784277 | 0.543914026 |
| 0.441698873 | 1.405665039 | 0.159823613 | 0.544002383 |
| 0.174220375 | -1.405521924 | 0.159866135 | 0.544056334 |
| 0.32977339 | -1.405474899 | 0.159880108 | 0.544056334 |
| 0.13745451 | -1.405433429 | 0.159892432 | 0.544056334 |
| 0.281069343 | 1.405431556 | 0.159892989 | 0.544056334 |
| 0.546520882 | -1.404756016 | 0.160093842 | 0.544679618 |
| 0.550372743 | -1.404721951 | 0.160103976 | 0.544679618 |
| 1.611096443 | -1.404589806 | 0.16014329 | 0.544679618 |
| 0.220672903 | -1.404575472 | 0.160147554 | 0.544679618 |
| 0.05506747 | -1.40454021 | 0.160158047 | 0.544679618 |
| 0.2298773 | 1.404510463 | 0.160166898 | 0.544679618 |
| 0.39832562 | -1.404500233 | 0.160169942 | 0.544679618 |
| 0.197331457 | 1.404308968 | 0.160226865 | 0.544827622 |
| 0.118064714 | 1.403981246 | 0.160324434 | 0.545113802 |
| 0.694324653 | 1.403910278 | 0.160345569 | 0.545140073 |
| 0.339772529 | -1.403858398 | 0.16036102 | 0.54514702 |
| 0.619967139 | 1.403638804 | 0.160426434 | 0.545312446 |
| 0.161089545 | 1.403604997 | 0.160436506 | 0.545312446 |
| 0.533658522 | -1.403435674 | 0.160486961 | 0.545438341 |
| 0.217437074 | 1.403194483 | 0.160558852 | 0.54563022 |
| 0.182302066 | -1.403149161 | 0.160572364 | 0.54563022 |
| 0.212430979 | -1.403043912 | 0.160603745 | 0.54563022 |
| 3.097873762 | -1.403028118 | 0.160608454 | 0.54563022 |
| 1.473237795 | -1.403021195 | 0.160610519 | 0.54563022 |

| | | | |
| --- | --- | --- | --- |
| 0.290758509 | -1.402748067 | 0.160691978 | 0.545861346 |
| 0.164877399 | 1.402565552 | 0.16074643 | 0.546000698 |
| 1.583881603 | 1.402476121 | 0.160773116 | 0.546045724 |
| 0.298627504 | 1.401861906 | 0.160956488 | 0.546471332 |
| 0.744170943 | -1.401804242 | 0.160973711 | 0.546471332 |
| 0.733750397 | 1.401783473 | 0.160979915 | 0.546471332 |
| 0.915531184 | -1.401732153 | 0.160995245 | 0.546471332 |
| 0.29989746 | -1.401693503 | 0.161006791 | 0.546471332 |
| 0.29989746 | -1.401693503 | 0.161006791 | 0.546471332 |
| 0.342843413 | -1.401667507 | 0.161014558 | 0.546471332 |
| 0.720787665 | -1.40165212 | 0.161019155 | 0.546471332 |
| 0.563733865 | -1.401651317 | 0.161019395 | 0.546471332 |
| 2.453632634 | -1.40157853 | 0.161041142 | 0.54649952 |
| 0.129392967 | 1.401489821 | 0.161067649 | 0.546507959 |
| 0.39538715 | -1.401480242 | 0.161070512 | 0.546507959 |
| 0.071126012 | -1.40134168 | 0.161111923 | 0.54652739 |
| 0.14635039 | 1.401326818 | 0.161116365 | 0.54652739 |
| 1.89441591 | -1.401314505 | 0.161120046 | 0.54652739 |
| 0.532826995 | -1.401230965 | 0.161145017 | 0.54652739 |
| 0.139906147 | -1.401230363 | 0.161145197 | 0.54652739 |
| 0.184155072 | 1.401185473 | 0.161158617 | 0.54652739 |
| 1.038669989 | 1.401146285 | 0.161170333 | 0.54652739 |
| 0.085044983 | -1.400990306 | 0.161216972 | 0.546626673 |
| 0.476873205 | -1.400958443 | 0.161226501 | 0.546626673 |
| 0.394069293 | -1.400570565 | 0.161342528 | 0.546922893 |
| 0.609023096 | -1.400531496 | 0.161354219 | 0.546922893 |
| 0.435475465 | -1.400499578 | 0.16136377 | 0.546922893 |
| 0.218214218 | -1.40048652 | 0.161367677 | 0.546922893 |
| 0.541137487 | -1.400374327 | 0.161401254 | 0.546991096 |
| 0.169418966 | -1.400276747 | 0.161430461 | 0.547016531 |
| 0.219801992 | 1.400244966 | 0.161439975 | 0.547016531 |
| 0.691880985 | -1.400214412 | 0.161449121 | 0.547016531 |
| 0.508285429 | 1.400079739 | 0.161489441 | 0.54710755 |
| 0.611023483 | 1.399940123 | 0.16153125 | 0.547203595 |
| 0.179187256 | -1.399779221 | 0.161579442 | 0.547276965 |
| 0.318373656 | -1.399772566 | 0.161581435 | 0.547276965 |
| 0.832413773 | 1.399732995 | 0.161593289 | 0.547276965 |
| 2.401322611 | -1.399490751 | 0.16166587 | 0.547361727 |
| 0.37884598 | -1.399468424 | 0.161672561 | 0.547361727 |
| 0.391112316 | 1.399444359 | 0.161679773 | 0.547361727 |
| 0.497547284 | -1.399416224 | 0.161688205 | 0.547361727 |
| 0.777243579 | 1.399401809 | 0.161692525 | 0.547361727 |
| 0.361172171 | -1.399379896 | 0.161699092 | 0.547361727 |
| 0.233695716 | 1.399249082 | 0.161738303 | 0.547448877 |
| 0.578965037 | 1.399106058 | 0.161781181 | 0.547548428 |

| | | | |
|---|---|---|---|
| 0.214110379 | -1.399048865 | 0.16179833 | 0.547560888 |
| 0.14888914 | 1.398908735 | 0.161840353 | 0.547657017 |
| 0.706429303 | -1.398864316 | 0.161853675 | 0.547657017 |
| 0.270886824 | -1.398779817 | 0.16187902 | 0.547693623 |
| 0.421797601 | -1.398695388 | 0.161904348 | 0.547693623 |
| 0.122712404 | 1.398653311 | 0.161916971 | 0.547693623 |
| 0.298688942 | -1.398648628 | 0.161918376 | 0.547693623 |
| 0.201016886 | -1.398599427 | 0.161933138 | 0.54769799 |
| 0.094543975 | -1.39850572 | 0.161961256 | 0.547747526 |
| 0.991561157 | 1.398364781 | 0.162003554 | 0.547826705 |
| 0.200557266 | 1.398321251 | 0.162016619 | 0.547826705 |
| 0.17520649 | 1.398272836 | 0.162031152 | 0.547826705 |
| 0.219390444 | -1.398248142 | 0.162038565 | 0.547826705 |
| 1.81786347 | 1.398165916 | 0.162063249 | 0.547864604 |
| 0.23851201 | 1.398068043 | 0.162092635 | 0.547918387 |
| 0.068736118 | 1.39799393 | 0.16211489 | 0.547948058 |
| 0.23495724 | -1.397852463 | 0.162157376 | 0.548043559 |
| 0.179932911 | 1.397810092 | 0.162170103 | 0.548043559 |
| 0.632540519 | -1.397604261 | 0.162231938 | 0.548196321 |
| 0.357569167 | -1.397569865 | 0.162242273 | 0.548196321 |
| 0.265390558 | 1.397475917 | 0.162270504 | 0.548246148 |
| 0.259272326 | -1.397154186 | 0.16236721 | 0.548525632 |
| 0.435370333 | -1.397110955 | 0.162380208 | 0.548525632 |
| 0.367652901 | -1.397033867 | 0.162403387 | 0.548558354 |
| 0.787417631 | -1.396980646 | 0.162419391 | 0.548566839 |
| 0.41662483 | -1.396917997 | 0.162438232 | 0.548584902 |
| 0.931198526 | -1.396708242 | 0.162501325 | 0.548752397 |
| 0.361577321 | -1.396573759 | 0.162541786 | 0.548843446 |
| 0.078724706 | -1.396211633 | 0.162650775 | 0.549135862 |
| 1.388979174 | -1.396196274 | 0.162655398 | 0.549135862 |
| 0.095553325 | -1.395978051 | 0.162721105 | 0.549150997 |
| 2.413445524 | -1.395950907 | 0.162729279 | 0.549150997 |
| 0.300590036 | -1.395947542 | 0.162730293 | 0.549150997 |
| 0.489584704 | 1.395947026 | 0.162730448 | 0.549150997 |
| 0.39456667 | -1.395920069 | 0.162738567 | 0.549150997 |
| 1.090745089 | -1.395908965 | 0.162741911 | 0.549150997 |
| 0.087809757 | 1.395822099 | 0.162768074 | 0.549150997 |
| 0.434142155 | -1.395784174 | 0.162779497 | 0.549150997 |
| 0.264807861 | 1.395777724 | 0.162781441 | 0.549150997 |
| 0.121743251 | 1.395731434 | 0.162795385 | 0.549152473 |
| 0.112291264 | 1.39539258 | 0.162897488 | 0.549451307 |
| 0.415373882 | 1.394869817 | 0.163055101 | 0.54993731 |
| 0.202537328 | -1.394788462 | 0.163079639 | 0.54997445 |
| 0.086262972 | -1.394670627 | 0.163115186 | 0.550045202 |
| 0.366715351 | 1.39462923 | 0.163127676 | 0.550045202 |

| | | | |
|---|---|---|---|
| 0.514306698 | 1.394583122 | 0.163141588 | 0.550046494 |
| 0.341252594 | -1.394399266 | 0.16319707 | 0.550113155 |
| 0.142674748 | -1.394360629 | 0.163208731 | 0.550113155 |
| 0.445577208 | -1.394305778 | 0.163225287 | 0.550113155 |
| 1.467992255 | 1.394300108 | 0.163226998 | 0.550113155 |
| 0.469197161 | -1.394293443 | 0.16322901 | 0.550113155 |
| 0.087715797 | 1.394158434 | 0.163269767 | 0.550186936 |
| 0.134953185 | -1.394131274 | 0.163277967 | 0.550186936 |
| 0.299681044 | 1.394008931 | 0.163314908 | 0.550265809 |
| 0.70896929 | 1.393603361 | 0.163437413 | 0.550632942 |
| 0.58467571 | -1.393446547 | 0.163484798 | 0.550724147 |
| 0.599180615 | 1.393408045 | 0.163496434 | 0.550724147 |
| 0.242782381 | -1.393379306 | 0.16350512 | 0.550724147 |
| 0.16628978 | -1.393201414 | 0.163558892 | 0.550859629 |
| 0.323411758 | 1.393132706 | 0.163579664 | 0.550883956 |
| 0.38440821 | -1.393078753 | 0.163595977 | 0.550893262 |
| 0.145088847 | -1.392946941 | 0.163635836 | 0.550981849 |
| 0.623900354 | -1.392830308 | 0.163671111 | 0.551054987 |
| 0.196170826 | -1.392775223 | 0.163687773 | 0.551062368 |
| 0.292779698 | -1.392733447 | 0.16370041 | 0.551062368 |
| 0.301688798 | -1.3925497 | 0.163756003 | 0.551162443 |
| 0.116018664 | 1.392541618 | 0.163758448 | 0.551162443 |
| 0.117686514 | 1.392470857 | 0.163779861 | 0.551162443 |
| 0.438622281 | -1.39240985 | 0.163798323 | 0.551162443 |
| 0.24757556 | 1.392402417 | 0.163800573 | 0.551162443 |
| 2.433770894 | 1.392300886 | 0.163831303 | 0.551162443 |
| 0.367274245 | 1.392275501 | 0.163838987 | 0.551162443 |
| 0.398676188 | 1.392244567 | 0.163848351 | 0.551162443 |
| 0.256855006 | 1.39223204 | 0.163852143 | 0.551162443 |
| 0.138034608 | -1.392109815 | 0.163889146 | 0.551194459 |
| 0.744162116 | -1.392099277 | 0.163892337 | 0.551194459 |
| 0.068824273 | -1.392066268 | 0.163902332 | 0.551194459 |
| 0.471770131 | -1.391887992 | 0.163956319 | 0.551330412 |
| 0.373658668 | 1.391637474 | 0.164032205 | 0.551503025 |
| 0.956068705 | 1.391628976 | 0.16403478 | 0.551503025 |
| 0.147970163 | 1.391532976 | 0.164063867 | 0.55155521 |
| 0.215670367 | 1.391487928 | 0.164077518 | 0.551555496 |
| 0.32361951 | 1.391325095 | 0.164126867 | 0.551675775 |
| 0.331142586 | -1.391081579 | 0.16420069 | 0.551878289 |
| 0.109854564 | -1.39101396 | 0.164221194 | 0.551894417 |
| 0.305153939 | -1.390976223 | 0.164232637 | 0.551894417 |
| 0.354163966 | 1.390867908 | 0.164265486 | 0.551937275 |
| 0.559871887 | -1.390844648 | 0.164272541 | 0.551937275 |
| 1.078471325 | 1.390740875 | 0.164304018 | 0.55195537 |
| 0.170451509 | -1.390710479 | 0.164313239 | 0.55195537 |

| | | | |
|---|---|---|---|
| 0.149168885 | 1.390692631 | 0.164318653 | 0.55195537 |
| 0.338113584 | -1.390622414 | 0.164339956 | 0.551981324 |
| 0.383718079 | 1.390081543 | 0.164504117 | 0.552487065 |
| 0.375332195 | -1.38998449 | 0.164533587 | 0.552530608 |
| 0.709625066 | -1.389949338 | 0.164544262 | 0.552530608 |
| 0.149579664 | 1.389886834 | 0.164563244 | 0.552548714 |
| 0.258987242 | -1.389756488 | 0.164602835 | 0.552636009 |
| 0.161555453 | 1.38965631 | 0.164633268 | 0.552692544 |
| 0.295216752 | 1.389531026 | 0.164671333 | 0.552774692 |
| 0.232317166 | -1.389446636 | 0.164696977 | 0.552815133 |
| 0.396797145 | -1.389383207 | 0.164716254 | 0.552834196 |
| 0.778598672 | -1.389098116 | 0.164802917 | 0.553079405 |
| 0.494578217 | 1.389025185 | 0.164825092 | 0.553095658 |
| 0.282631145 | -1.388982776 | 0.164837988 | 0.553095658 |
| 0.519804396 | -1.388947975 | 0.164848571 | 0.553095658 |
| 0.248698159 | 1.388556115 | 0.16496777 | 0.553449921 |
| 0.837554223 | 1.388455731 | 0.164998316 | 0.553506727 |
| 0.1249846 | 1.388248696 | 0.165061329 | 0.553672429 |
| 1.12160078 | 1.388146185 | 0.165092535 | 0.553731422 |
| 0.359231104 | 1.387995046 | 0.165138554 | 0.553840082 |
| 0.979412443 | -1.387926565 | 0.165159408 | 0.553864335 |
| 0.269266121 | -1.387595326 | 0.165260306 | 0.55415699 |
| 0.131744658 | -1.387263008 | 0.165361579 | 0.554423906 |
| 0.27154466 | -1.38724464 | 0.165367178 | 0.554423906 |
| 0.113988962 | -1.387168627 | 0.165390349 | 0.554445218 |
| 0.180450595 | -1.387134322 | 0.165400808 | 0.554445218 |
| 0.202274809 | 1.387026141 | 0.165433792 | 0.554510066 |
| 0.368510645 | -1.38691646 | 0.165467238 | 0.554576454 |
| 0.956557885 | 1.386762498 | 0.165514196 | 0.554688113 |
| 0.513984732 | 1.386705862 | 0.165531472 | 0.554700288 |
| 0.131945625 | 1.386637877 | 0.165552212 | 0.554724069 |
| 0.34372254 | 1.386566677 | 0.165573935 | 0.554751138 |
| 0.439721691 | -1.386510642 | 0.165591033 | 0.554762707 |
| 0.094013437 | -1.386416662 | 0.165619711 | 0.55481307 |
| 0.158074806 | 1.386353914 | 0.165638861 | 0.554831507 |
| 0.756652189 | 1.386226815 | 0.165677656 | 0.554915738 |
| 0.656246724 | -1.386002422 | 0.165746164 | 0.555099467 |
| 3.109795028 | -1.3858706 | 0.16578642 | 0.555188555 |
| 0.350470898 | -1.385607822 | 0.165866688 | 0.555239092 |
| 1.011373471 | 1.385547669 | 0.165885067 | 0.555239092 |
| 0.462774713 | -1.385547081 | 0.165885247 | 0.555239092 |
| 1.885413523 | -1.385545944 | 0.165885594 | 0.555239092 |
| 0.771088332 | -1.385537993 | 0.165888024 | 0.555239092 |
| 0.361134348 | -1.385536084 | 0.165888607 | 0.555239092 |
| 0.96212556 | 1.385508273 | 0.165897105 | 0.555239092 |

| | | | |
|---|---|---|---|
| 0.396334509 | -1.385438888 | 0.165918307 | 0.555251152 |
| 0.094197325 | -1.385407099 | 0.165928022 | 0.555251152 |
| 2.480135839 | 1.38534484 | 0.165947049 | 0.555269123 |
| 0.424903696 | 1.385207505 | 0.165989027 | 0.555363878 |
| 1.621244923 | -1.384959623 | 0.166064814 | 0.555571727 |
| 2.488374769 | -1.38464202 | 0.166161956 | 0.555817891 |
| 0.561316823 | -1.384629666 | 0.166165735 | 0.555817891 |
| 2.461442284 | 1.384530318 | 0.166196131 | 0.555873832 |
| 0.265745905 | 1.384449841 | 0.166220757 | 0.555910465 |
| 0.639865574 | 1.384030509 | 0.166349113 | 0.556243441 |
| 0.298359789 | -1.383994889 | 0.16636002 | 0.556243441 |
| 0.157954209 | 1.383990506 | 0.166361362 | 0.556243441 |
| 1.057416392 | -1.3837744 | 0.166427544 | 0.556414094 |
| 0.434881324 | -1.383734482 | 0.166439771 | 0.556414094 |
| 0.541472927 | 1.383622504 | 0.166474074 | 0.556483014 |
| 0.07808995 | -1.383535823 | 0.166500631 | 0.556526032 |
| 0.284643998 | -1.383308181 | 0.16657039 | 0.556676476 |
| 0.541791212 | -1.38329959 | 0.166573024 | 0.556676476 |
| 0.095243908 | -1.383158573 | 0.166616249 | 0.556775167 |
| 1.039904181 | 1.383107073 | 0.166632037 | 0.556782164 |
| 0.406700706 | -1.382991211 | 0.166667561 | 0.556804485 |
| 0.573996015 | -1.382955963 | 0.166678369 | 0.556804485 |
| 1.468690604 | 1.38295129 | 0.166679802 | 0.556804485 |
| 0.699797311 | 1.382772374 | 0.166734672 | 0.556942023 |
| 0.308125716 | -1.382442828 | 0.166835774 | 0.557222782 |
| 0.36952694 | 1.382368723 | 0.166858514 | 0.557222782 |
| 0.106247845 | 1.382349319 | 0.166864469 | 0.557222782 |
| 0.310206239 | -1.382319748 | 0.166873545 | 0.557222782 |
| 0.149089243 | -1.382209388 | 0.166907418 | 0.557290122 |
| 0.332211522 | 1.382130963 | 0.166931493 | 0.557324736 |
| 1.010019953 | 1.382082318 | 0.166946427 | 0.557328831 |
| 0.684109061 | 1.38198075 | 0.166977612 | 0.557387171 |
| 0.088219006 | 1.381885345 | 0.167006908 | 0.557396176 |
| 0.341246122 | 1.381794541 | 0.167034796 | 0.557396176 |
| 0.510186406 | -1.381794318 | 0.167034864 | 0.557396176 |
| 0.081875788 | -1.381793397 | 0.167035147 | 0.557396176 |
| 0.237001888 | -1.381683436 | 0.167068922 | 0.557410948 |
| 1.474602202 | -1.381646828 | 0.167080168 | 0.557410948 |
| 0.506937749 | -1.381645087 | 0.167080703 | 0.557410948 |
| 0.641222317 | -1.381440903 | 0.167143437 | 0.557560165 |
| 0.227049607 | -1.381410248 | 0.167152857 | 0.557560165 |
| 0.100742497 | 1.381232921 | 0.167207356 | 0.557696199 |
| 0.102993475 | 1.381145234 | 0.16723431 | 0.557706254 |
| 0.317693046 | -1.381131666 | 0.167238481 | 0.557706254 |
| 0.664193129 | -1.381089247 | 0.167251521 | 0.557706254 |

| | | | |
|---|---|---|---|
| 0.605991005 | 1.380918597 | 0.167303991 | 0.557835466 |
| 0.111883863 | -1.380839228 | 0.167328399 | 0.557850485 |
| 0.371175363 | 1.380814719 | 0.167335937 | 0.557850485 |
| 0.156818163 | -1.380516633 | 0.167427632 | 0.558110409 |
| 0.094400752 | 1.380441008 | 0.167450901 | 0.558119718 |
| 0.125769487 | 1.380376161 | 0.167470856 | 0.558119718 |
| 0.968126409 | -1.380373724 | 0.167471606 | 0.558119718 |
| 0.295409556 | -1.380224245 | 0.167517611 | 0.558227279 |
| 0.386727005 | 1.380132723 | 0.167545784 | 0.558275403 |
| 0.091036122 | -1.379902907 | 0.167616541 | 0.558427705 |
| 1.553947949 | 1.37989505 | 0.167618961 | 0.558427705 |
| 1.372950654 | -1.379833351 | 0.167637962 | 0.558445247 |
| 1.061252456 | 1.379689158 | 0.167682372 | 0.558489066 |
| 0.404304968 | 1.379678162 | 0.16768576 | 0.558489066 |
| 1.011347323 | 1.379608283 | 0.167707286 | 0.558489066 |
| 0.451987869 | 1.379590081 | 0.167712893 | 0.558489066 |
| 1.936113946 | -1.379549184 | 0.167725493 | 0.558489066 |
| 0.331442048 | -1.379515443 | 0.167735888 | 0.558489066 |
| 0.136471353 | -1.379476983 | 0.167747738 | 0.558489066 |
| 0.090259173 | 1.37940777 | 0.167769065 | 0.558489066 |
| 0.696506133 | 1.379389348 | 0.167774742 | 0.558489066 |
| 0.526601901 | -1.379195381 | 0.167834522 | 0.558613004 |
| 0.209717329 | 1.379151136 | 0.16784816 | 0.558613004 |
| 0.610364881 | -1.379117021 | 0.167858677 | 0.558613004 |
| 0.081017627 | 1.379086074 | 0.167868217 | 0.558613004 |
| 0.74522858 | 1.37904568 | 0.16788067 | 0.558613004 |
| 0.368751624 | -1.378977992 | 0.16790154 | 0.558636726 |
| 0.171172036 | 1.378871738 | 0.167934303 | 0.558661556 |
| 0.402567356 | 1.378826175 | 0.167948354 | 0.558661556 |
| 1.970002404 | 1.378820114 | 0.167950224 | 0.558661556 |
| 0.444160532 | -1.378593993 | 0.16801997 | 0.558842737 |
| 0.0957266 | -1.378511155 | 0.168045526 | 0.558842737 |
| 0.292467376 | -1.378482397 | 0.168054399 | 0.558842737 |
| 1.104572235 | -1.378465307 | 0.168059672 | 0.558842737 |
| 0.32527974 | 1.378362433 | 0.168091416 | 0.558902584 |
| 0.67330103 | -1.378314615 | 0.168106173 | 0.558905943 |
| 0.48749863 | -1.378214995 | 0.168136919 | 0.558962457 |
| 1.011368019 | 1.378087352 | 0.16817632 | 0.559005892 |
| 0.17789102 | -1.378083588 | 0.168177482 | 0.559005892 |
| 0.127944122 | -1.37798441 | 0.168208102 | 0.559061963 |
| 0.133214191 | 1.377876464 | 0.168241433 | 0.559127038 |
| 0.370523535 | 1.377738367 | 0.168284081 | 0.559223063 |
| 1.485247642 | -1.377403079 | 0.168387662 | 0.559504037 |
| 1.048431295 | -1.37737559 | 0.168396156 | 0.559504037 |
| 0.563298346 | 1.377257928 | 0.168432518 | 0.559579123 |

| | | | |
| --- | --- | --- | --- |
| 0.433674976 | -1.376927011 | 0.168534815 | 0.559852197 |
| 0.76054855 | -1.376781216 | 0.1685799 | 0.559852197 |
| 0.474259596 | -1.376770852 | 0.168583105 | 0.559852197 |
| 0.763933716 | 1.376730558 | 0.168595567 | 0.559852197 |
| 0.357876692 | 1.376694169 | 0.168606822 | 0.559852197 |
| 0.956343435 | -1.376641401 | 0.168623144 | 0.559852197 |
| 1.414929123 | -1.376637436 | 0.168624371 | 0.559852197 |
| 0.14169664 | -1.376635818 | 0.168624871 | 0.559852197 |
| 0.37961461 | 1.376509375 | 0.168663987 | 0.559936342 |
| 0.4921351 | -1.376296767 | 0.168729773 | 0.560024989 |
| 0.104908804 | 1.37625499 | 0.168742703 | 0.560024989 |
| 1.086810659 | 1.376155328 | 0.168773549 | 0.560024989 |
| 0.45327546 | 1.376069353 | 0.168800163 | 0.560024989 |
| 0.266838855 | 1.376068796 | 0.168800335 | 0.560024989 |
| 1.547245911 | 1.376066067 | 0.16880118 | 0.560024989 |
| 0.237668516 | 1.376035099 | 0.168810767 | 0.560024989 |
| 0.338022622 | 1.376025171 | 0.168813841 | 0.560024989 |
| 0.457032432 | 1.376004744 | 0.168820164 | 0.560024989 |
| 0.193410866 | 1.375978048 | 0.16882843 | 0.560024989 |
| 0.172560451 | 1.3757869 | 0.168887618 | 0.560098066 |
| 0.188747161 | 1.375776767 | 0.168890756 | 0.560098066 |
| 0.195814295 | 1.375773438 | 0.168891787 | 0.560098066 |
| 1.508420973 | 1.375536347 | 0.168965225 | 0.560295908 |
| 0.198560614 | 1.37517771 | 0.169076357 | 0.560598103 |
| 0.611597918 | -1.375146045 | 0.169086172 | 0.560598103 |
| 0.359247701 | 1.375108786 | 0.169097721 | 0.560598103 |
| 0.352082802 | -1.374998542 | 0.169131897 | 0.560665688 |
| 0.791775767 | -1.374853904 | 0.169176742 | 0.560768628 |
| 0.38897528 | -1.374710416 | 0.169221241 | 0.560864513 |
| 2.433051922 | 1.374671667 | 0.169233259 | 0.560864513 |
| 1.438529484 | -1.374556454 | 0.169268997 | 0.560923225 |
| 0.243434135 | -1.374525605 | 0.169278567 | 0.560923225 |
| 0.475731444 | -1.374368255 | 0.169327386 | 0.560996925 |
| 0.087272196 | 1.374364973 | 0.169328404 | 0.560996925 |
| 1.28299081 | 1.374271327 | 0.169357464 | 0.561047485 |
| 0.191888491 | -1.374179223 | 0.169386049 | 0.561096463 |
| 1.409587861 | -1.373941714 | 0.169459778 | 0.561247628 |
| 0.544789537 | 1.37389678 | 0.16947373 | 0.561247628 |
| 0.649872235 | -1.373878294 | 0.169479469 | 0.561247628 |
| 0.233057156 | 1.373854363 | 0.1694869 | 0.561247628 |
| 0.730358499 | 1.373726456 | 0.16952662 | 0.561263711 |
| 0.234339492 | 1.373706592 | 0.16953279 | 0.561263711 |
| 0.110516806 | 1.373705367 | 0.16953317 | 0.561263711 |
| 0.20065693 | -1.373655566 | 0.169548637 | 0.561267639 |
| 0.563115214 | -1.373612655 | 0.169561966 | 0.561267639 |

| | | | |
| --- | --- | --- | --- |
| 0.249526581 | -1.373506472 | 0.169594951 | 0.561311532 |
| 0.152521031 | -1.373473672 | 0.169605141 | 0.561311532 |
| 0.437747938 | 1.373436648 | 0.169616643 | 0.561311532 |
| 2.447271178 | -1.373137774 | 0.16970952 | 0.561563793 |
| 0.168512801 | 1.373072078 | 0.16972994 | 0.561563793 |
| 0.817571515 | 1.373058031 | 0.169734307 | 0.561563793 |
| 0.171167861 | 1.372785698 | 0.169818978 | 0.561631467 |
| 0.405810101 | 1.372783166 | 0.169819766 | 0.561631467 |
| 2.460595068 | -1.372763788 | 0.169825792 | 0.561631467 |
| 0.381818405 | -1.372721097 | 0.169839068 | 0.561631467 |
| 0.726319662 | 1.372711912 | 0.169841924 | 0.561631467 |
| 0.456932881 | 1.372633496 | 0.169866313 | 0.561631467 |
| 0.377696362 | -1.372616765 | 0.169871517 | 0.561631467 |
| 0.467240971 | 1.372469165 | 0.169917431 | 0.561631467 |
| 0.279174271 | -1.372454666 | 0.169921942 | 0.561631467 |
| 0.186091424 | -1.372448327 | 0.169923914 | 0.561631467 |
| 2.43598736 | -1.372407975 | 0.169936469 | 0.561631467 |
| 0.634277127 | 1.372377913 | 0.169945822 | 0.561631467 |
| 1.029056334 | -1.372370462 | 0.169948141 | 0.561631467 |
| 0.376036398 | 1.372348709 | 0.169954909 | 0.561631467 |
| 0.310598099 | 1.372249902 | 0.169985655 | 0.561631467 |
| 0.225304191 | 1.372242845 | 0.169987852 | 0.561631467 |
| 1.157117919 | 1.372237252 | 0.169989592 | 0.561631467 |
| 0.186270635 | -1.372161645 | 0.170013122 | 0.561663568 |
| 0.262945961 | -1.37209176 | 0.170034874 | 0.561689789 |
| 0.197216879 | -1.372009543 | 0.170060467 | 0.561728692 |
| 0.563651205 | 1.37183039 | 0.170116244 | 0.561756549 |
| 0.122033356 | -1.371821576 | 0.170118989 | 0.561756549 |
| 0.452080825 | 1.371816379 | 0.170120607 | 0.561756549 |
| 0.21909352 | -1.371804946 | 0.170124167 | 0.561756549 |
| 0.070681478 | 1.371458705 | 0.170232008 | 0.561954987 |
| 1.182976272 | 1.371420239 | 0.170243992 | 0.561954987 |
| 0.109040079 | 1.371419636 | 0.17024418 | 0.561954987 |
| 2.466371054 | -1.371392384 | 0.17025267 | 0.561954987 |
| 0.226514989 | 1.371390137 | 0.17025337 | 0.561954987 |
| 0.121132364 | -1.371337229 | 0.170269855 | 0.561963777 |
| 0.67082487 | 1.370787849 | 0.1704411 | 0.562446376 |
| 0.702105242 | -1.370752371 | 0.170452163 | 0.562446376 |
| 0.354579736 | -1.370735003 | 0.170457579 | 0.562446376 |
| 0.397843107 | 1.370687531 | 0.170472383 | 0.562449579 |
| 0.229981206 | -1.370206275 | 0.17062252 | 0.562899255 |
| 1.079406969 | -1.370132349 | 0.170645592 | 0.562929693 |
| 0.808352053 | 1.370045475 | 0.170672707 | 0.562973463 |
| 0.181162118 | 1.369974379 | 0.1706949 | 0.56299643 |
| 0.287909819 | -1.369930662 | 0.170708547 | 0.56299643 |

| | | | |
|---|---|---|---|
| 1.013500987 | -1.3698901 | 0.170721211 | 0.56299643 |
| 0.241178923 | 1.369421468 | 0.170867567 | 0.563433379 |
| 0.200514569 | -1.369338254 | 0.170893566 | 0.563439451 |
| 0.450891065 | -1.369255297 | 0.170919486 | 0.563439451 |
| 0.467862883 | 1.369234189 | 0.170926082 | 0.563439451 |
| 0.121909568 | -1.369233334 | 0.170926349 | 0.563439451 |
| 0.443241425 | -1.369193814 | 0.170938699 | 0.563439451 |
| 0.298864283 | -1.369038754 | 0.170987161 | 0.563500224 |
| 0.356295417 | -1.36897296 | 0.171007728 | 0.563500224 |
| 0.578990526 | 1.368968135 | 0.171009236 | 0.563500224 |
| 1.898165424 | 1.368957454 | 0.171012575 | 0.563500224 |
| 0.113442229 | -1.368911347 | 0.171026989 | 0.56350205 |
| 0.393173988 | -1.368845879 | 0.171047456 | 0.563502488 |
| 0.129811703 | -1.368822261 | 0.171054841 | 0.563502488 |
| 0.173817468 | 1.368709478 | 0.171090106 | 0.563573 |
| 0.955898796 | 1.368436592 | 0.171175457 | 0.563808468 |
| 1.173828384 | -1.368281635 | 0.171223937 | 0.563922465 |
| 0.7181027 | 1.368217093 | 0.171244133 | 0.563943298 |
| 1.110368182 | -1.368169133 | 0.171259141 | 0.563946035 |
| 1.333567654 | -1.368125791 | 0.171272705 | 0.563946035 |
| 1.013136784 | -1.368077766 | 0.171287736 | 0.563949855 |
| 0.656756177 | -1.367985886 | 0.171316494 | 0.563965412 |
| 1.515019623 | -1.367974038 | 0.171320203 | 0.563965412 |
| 0.277571719 | -1.367856671 | 0.171356945 | 0.564040695 |
| 0.151029728 | 1.367805788 | 0.171372875 | 0.564047468 |
| 0.602437674 | -1.367600504 | 0.171437159 | 0.564213372 |
| 1.429924554 | -1.367350397 | 0.171515502 | 0.564423023 |
| 0.497620183 | 1.367308508 | 0.171528626 | 0.564423023 |
| 1.074058849 | -1.367097996 | 0.171594591 | 0.564570753 |
| 0.53784348 | -1.367057189 | 0.171607381 | 0.564570753 |
| 0.122487311 | -1.367032309 | 0.171615179 | 0.564570753 |
| 0.214741114 | -1.366973731 | 0.171633539 | 0.564585473 |
| 0.440581591 | -1.366879355 | 0.171663124 | 0.564591773 |
| 0.527563098 | 1.366879026 | 0.171663227 | 0.564591773 |
| 0.302057079 | 1.366763733 | 0.171699374 | 0.56466498 |
| 0.195391355 | -1.366699348 | 0.171719562 | 0.564685697 |
| 0.234654035 | -1.366568347 | 0.171760644 | 0.564775113 |
| 0.477894246 | -1.366459194 | 0.17179488 | 0.564842006 |
| 0.378563937 | -1.366392641 | 0.171815757 | 0.564864968 |
| 0.130034342 | -1.366321574 | 0.171838052 | 0.564892588 |
| 0.292183907 | 1.366213115 | 0.171872082 | 0.564929959 |
| 0.382878248 | 1.366196774 | 0.17187721 | 0.564929959 |
| 0.543877884 | -1.366103485 | 0.171906485 | 0.564980507 |
| 0.085819921 | 1.365944559 | 0.171956365 | 0.565098763 |
| 0.304744303 | -1.365662484 | 0.172044925 | 0.56532186 |

| | | | |
|---|---|---|---|
| 1.017665504 | -1.365639759 | 0.172052061 | 0.56532186 |
| 1.024496047 | 1.365292561 | 0.172161116 | 0.56559878 |
| 0.616692787 | 1.365282866 | 0.172164162 | 0.56559878 |
| 1.658580017 | -1.365195679 | 0.172191556 | 0.565599111 |
| 0.672128268 | 1.36512302 | 0.172214388 | 0.565599111 |
| 1.435181621 | 1.365092341 | 0.172224029 | 0.565599111 |
| 1.868329584 | 1.365074173 | 0.172229739 | 0.565599111 |
| 1.039581102 | 1.365061191 | 0.172233819 | 0.565599111 |
| 0.217193477 | -1.36498415 | 0.172258032 | 0.565632939 |
| 0.09990714 | 1.364870884 | 0.172293635 | 0.565678795 |
| 0.332586074 | -1.36481119 | 0.172312401 | 0.565678795 |
| 0.387667293 | -1.364806943 | 0.172313736 | 0.565678795 |
| 0.429156627 | -1.364597206 | 0.172379683 | 0.565786586 |
| 1.576404201 | -1.364571929 | 0.172387632 | 0.565786586 |
| 0.196809566 | 1.364515679 | 0.172405323 | 0.565786586 |
| 2.47331295 | -1.364430095 | 0.172432241 | 0.565786586 |
| 0.516272416 | 1.364427869 | 0.172432942 | 0.565786586 |
| 0.37982677 | 1.364414794 | 0.172437055 | 0.565786586 |
| 0.177578144 | 1.3643566 | 0.17245536 | 0.565786586 |
| 0.423056282 | 1.364337575 | 0.172461345 | 0.565786586 |
| 1.367241698 | 1.364304302 | 0.172471812 | 0.565786586 |
| 0.718095543 | 1.364142485 | 0.172522726 | 0.565877001 |
| 1.078170259 | 1.364128235 | 0.17252721 | 0.565877001 |
| 0.644962382 | 1.364037365 | 0.172555806 | 0.565896631 |
| 0.97436282 | -1.363949822 | 0.172583359 | 0.565896631 |
| 0.175117363 | 1.363941688 | 0.172585919 | 0.565896631 |
| 0.295867156 | 1.363932316 | 0.172588869 | 0.565896631 |
| 0.797922708 | 1.363878937 | 0.172605671 | 0.565906086 |
| 0.2380888 | 1.363731516 | 0.172652081 | 0.565973608 |
| 0.348278012 | -1.36370411 | 0.17266071 | 0.565973608 |
| 0.637834765 | 1.363680872 | 0.172668027 | 0.565973608 |
| 0.216654423 | 1.363601244 | 0.1726931 | 0.566010163 |
| 0.051025021 | 1.363427283 | 0.172747887 | 0.566132803 |
| 0.250140908 | 1.363394012 | 0.172758367 | 0.566132803 |
| 0.176332736 | 1.363184942 | 0.172824232 | 0.566302999 |
| 0.355446355 | -1.363103545 | 0.17284988 | 0.566341398 |
| 0.09470226 | -1.363006794 | 0.172880369 | 0.566395653 |
| 0.484846293 | -1.362944352 | 0.172900049 | 0.566406537 |
| 0.218472518 | -1.362833435 | 0.172935011 | 0.566406537 |
| 0.232781858 | -1.362807104 | 0.172943312 | 0.566406537 |
| 0.574198339 | -1.36279165 | 0.172948184 | 0.566406537 |
| 0.12050801 | -1.362775272 | 0.172953347 | 0.566406537 |
| 0.105377533 | -1.362714052 | 0.172972647 | 0.566424122 |
| 0.250807671 | 1.362655445 | 0.172991126 | 0.566439011 |
| 0.198698051 | -1.362550241 | 0.1730243 | 0.566490225 |

| | | | |
|---|---|---|---|
| 0.777947273 | 1.362508421 | 0.173037488 | 0.566490225 |
| 0.173509386 | -1.36246796 | 0.173050249 | 0.566490225 |
| 0.521247473 | -1.362409764 | 0.173068604 | 0.566490225 |
| 0.560602056 | 1.362384946 | 0.173076432 | 0.566490225 |
| 0.739683794 | 1.362308132 | 0.173100662 | 0.566498237 |
| 0.238278092 | -1.362274865 | 0.173111157 | 0.566498237 |
| 1.231850307 | -1.36224468 | 0.17312068 | 0.566498237 |
| 0.482428509 | 1.362098981 | 0.17316665 | 0.566595757 |
| 1.474813245 | 1.362020425 | 0.173191439 | 0.566595757 |
| 0.592049207 | 1.361948053 | 0.17321428 | 0.566595757 |
| 0.277953645 | -1.361918753 | 0.173223527 | 0.566595757 |
| 0.561607177 | -1.361908608 | 0.173226729 | 0.566595757 |
| 0.721607005 | 1.361852704 | 0.173244375 | 0.566595757 |
| 0.395916911 | 1.361841121 | 0.173248031 | 0.566595757 |
| 0.446842276 | 1.361677324 | 0.173299741 | 0.566674895 |
| 0.168599547 | 1.361676172 | 0.173300104 | 0.566674895 |
| 0.379971774 | -1.361383173 | 0.173392631 | 0.566890206 |
| 1.107295562 | -1.361379356 | 0.173393837 | 0.566890206 |
| 0.368198796 | -1.361293746 | 0.173420879 | 0.566915195 |
| 0.629763364 | -1.361260833 | 0.173431276 | 0.566915195 |
| 0.122048301 | -1.361212167 | 0.17344665 | 0.566915195 |
| 0.132746037 | -1.361178605 | 0.173457254 | 0.566915195 |
| 0.620453873 | -1.36100462 | 0.173512229 | 0.567049291 |
| 0.263751124 | 1.360788627 | 0.173580497 | 0.567223183 |
| 0.099045541 | -1.360697254 | 0.173609383 | 0.567223183 |
| 0.545980142 | -1.36065739 | 0.173621986 | 0.567223183 |
| 0.201112575 | 1.360576485 | 0.173647567 | 0.567223183 |
| 0.076373631 | -1.360553808 | 0.173654738 | 0.567223183 |
| 0.602001296 | -1.360553452 | 0.17365485 | 0.567223183 |
| 0.081894523 | -1.360527373 | 0.173663097 | 0.567223183 |
| 1.960754298 | -1.360473551 | 0.173680117 | 0.567233208 |
| 0.222186227 | -1.360364345 | 0.173714656 | 0.567300439 |
| 0.117998246 | -1.360221816 | 0.173759741 | 0.567358508 |
| 0.388695303 | -1.360219904 | 0.173760346 | 0.567358508 |
| 0.095360334 | 1.359972524 | 0.173838619 | 0.567568502 |
| 0.588095595 | 1.359863076 | 0.173873258 | 0.567636013 |
| 0.089062552 | -1.359595991 | 0.173957808 | 0.567825295 |
| 0.176729158 | -1.359591692 | 0.173959169 | 0.567825295 |
| 0.454921032 | 1.359502777 | 0.173987323 | 0.567871605 |
| 0.503696157 | -1.359436665 | 0.174008259 | 0.567880674 |
| 0.399237991 | -1.359405794 | 0.174018036 | 0.567880674 |
| 2.443601087 | -1.359303294 | 0.174050501 | 0.567927116 |
| 0.348565728 | 1.35927266 | 0.174060204 | 0.567927116 |
| 0.641636816 | 1.35917985 | 0.174089605 | 0.567943009 |
| 0.123852928 | -1.359141334 | 0.174101807 | 0.567943009 |

| | | | |
|---|---|---|---|
| 1.303619953 | -1.359125001 | 0.174106982 | 0.567943009 |
| 0.691527423 | 1.359024892 | 0.174138701 | 0.567969957 |
| 0.133696102 | 1.358990913 | 0.174149468 | 0.567969957 |
| 0.621141844 | -1.358940569 | 0.174165422 | 0.567969957 |
| 0.300602995 | -1.358922587 | 0.174171121 | 0.567969957 |
| 0.986810337 | -1.358855388 | 0.174192418 | 0.567993851 |
| 0.082820004 | -1.358727642 | 0.174232909 | 0.568080323 |
| 0.071172138 | 1.358613089 | 0.174269225 | 0.568123783 |
| 0.318514408 | 1.358597445 | 0.174274185 | 0.568123783 |
| 0.625848483 | 1.358534102 | 0.174294269 | 0.568143702 |
| 0.456832193 | -1.358316036 | 0.174363424 | 0.568323561 |
| 0.418234675 | -1.358204033 | 0.174398951 | 0.568393792 |
| 0.670810431 | -1.358112891 | 0.174427865 | 0.568442462 |
| 0.183927825 | -1.358012576 | 0.174459694 | 0.568479797 |
| 0.198112161 | -1.357982054 | 0.174469379 | 0.568479797 |
| 0.664830308 | -1.357944588 | 0.174481268 | 0.568479797 |
| 0.63218131 | -1.357718995 | 0.174552867 | 0.568667506 |
| 0.270998393 | 1.357526737 | 0.174613904 | 0.568802813 |
| 1.115020879 | -1.357433282 | 0.174643579 | 0.568802813 |
| 0.272036743 | -1.357431591 | 0.174644116 | 0.568802813 |
| 0.2898718 | -1.35741193 | 0.17465036 | 0.568802813 |
| 0.456457446 | 1.357355855 | 0.174668168 | 0.568815248 |
| 0.555425082 | 1.357128885 | 0.174740262 | 0.569004451 |
| 0.123616658 | 1.357069707 | 0.174759063 | 0.569020099 |
| 0.256229918 | -1.35701473 | 0.17477653 | 0.569031403 |
| 0.759243013 | -1.356697423 | 0.174877372 | 0.569314131 |
| 0.57310328 | -1.356551069 | 0.174923898 | 0.569418239 |
| 0.560327562 | 1.356508726 | 0.174937361 | 0.569418239 |
| 0.35086286 | 1.356448261 | 0.174956587 | 0.569435231 |
| 0.260952553 | -1.356161095 | 0.175047917 | 0.569686883 |
| 0.278479034 | 1.355826304 | 0.17515444 | 0.569987932 |
| 0.212298109 | 1.355646474 | 0.175211678 | 0.570049256 |
| 0.183863444 | 1.355646039 | 0.175211816 | 0.570049256 |
| 0.122957782 | -1.35559569 | 0.175227844 | 0.570049256 |
| 0.43606863 | -1.355581708 | 0.175232295 | 0.570049256 |
| 0.35336523 | 1.35550038 | 0.175258188 | 0.570049256 |
| 0.537232124 | -1.355478419 | 0.17526518 | 0.570049256 |
| 0.298277174 | 1.355431144 | 0.175280233 | 0.570049256 |
| 0.376829864 | -1.355414761 | 0.175285449 | 0.570049256 |
| 1.137818901 | 1.355238634 | 0.175341539 | 0.57018606 |
| 0.158288906 | 1.355085154 | 0.175390428 | 0.570299427 |
| 0.316791886 | -1.355009667 | 0.175414477 | 0.570332012 |
| 0.082121856 | 1.354723066 | 0.175505806 | 0.570583325 |
| 0.263219928 | -1.354552809 | 0.175560078 | 0.570714131 |
| 0.130443769 | -1.354474004 | 0.175585201 | 0.57075017 |

| | | | |
|---|---|---|---|
| 1.198394882 | -1.354376455 | 0.175616305 | 0.570805639 |
| 0.281816588 | 1.354210662 | 0.175669178 | 0.570931851 |
| 0.145874599 | 1.353806357 | 0.175798165 | 0.571305395 |
| 0.787078194 | 1.353714189 | 0.175827579 | 0.571321189 |
| 0.055276343 | -1.353703068 | 0.175831129 | 0.571321189 |
| 0.392242669 | -1.353603664 | 0.175862857 | 0.571378621 |
| 0.246909515 | -1.353517759 | 0.175890281 | 0.571422056 |
| 0.516159807 | 1.353420525 | 0.175921324 | 0.571432203 |
| 0.234793818 | -1.353419932 | 0.175921513 | 0.571432203 |
| 0.729476262 | 1.353158299 | 0.176005064 | 0.571657925 |
| 0.264188253 | 1.353107662 | 0.176021238 | 0.57166479 |
| 0.126865365 | 1.353038038 | 0.176043479 | 0.571691354 |
| 0.281655091 | 1.352936274 | 0.17607599 | 0.571751265 |
| 0.44212323 | 1.352889246 | 0.176091016 | 0.571754393 |
| 0.495342202 | -1.35278924 | 0.176122971 | 0.571812486 |
| 0.158236399 | 1.352703448 | 0.176150388 | 0.571855836 |
| 0.829706996 | 1.352564355 | 0.176194846 | 0.571954496 |
| 0.095102529 | 1.352347989 | 0.17626402 | 0.572133363 |
| 1.053021209 | -1.35221986 | 0.176304992 | 0.572220216 |
| 1.114799948 | -1.352176294 | 0.176318925 | 0.572220216 |
| 0.112553747 | -1.352080162 | 0.176349673 | 0.572237609 |
| 1.060005561 | -1.352071532 | 0.176352433 | 0.572237609 |
| 0.205300666 | 1.351621041 | 0.176496576 | 0.572642252 |
| 0.319127286 | -1.351593767 | 0.176505305 | 0.572642252 |
| 0.283672035 | -1.351530995 | 0.176525398 | 0.572661743 |
| 0.13037891 | 1.351065076 | 0.176674587 | 0.573099998 |
| 0.139075722 | 1.350958007 | 0.176708885 | 0.573165523 |
| 0.111124936 | -1.350815624 | 0.176754502 | 0.573267752 |
| 0.234864193 | 1.350452356 | 0.176870927 | 0.573562007 |
| 0.71969824 | 1.350423855 | 0.176880063 | 0.573562007 |
| 0.53860347 | 1.350400502 | 0.17688755 | 0.573562007 |
| 0.98801612 | -1.350325997 | 0.176911437 | 0.573566469 |
| 0.154806258 | 1.35030821 | 0.17691714 | 0.573566469 |
| 0.335920323 | -1.350181323 | 0.176957828 | 0.573603016 |
| 0.245091785 | 1.350176392 | 0.176959409 | 0.573603016 |
| 0.168748165 | 1.350141068 | 0.176970737 | 0.573603016 |
| 1.52150558 | -1.349925122 | 0.177040002 | 0.573781779 |
| 0.133808534 | -1.349602061 | 0.177143663 | 0.574059296 |
| 0.540589261 | 1.349497961 | 0.177177075 | 0.574059296 |
| 2.401578939 | -1.349469775 | 0.177186122 | 0.574059296 |
| 0.326079322 | 1.349443744 | 0.177194478 | 0.574059296 |
| 0.428446928 | 1.349438299 | 0.177196226 | 0.574059296 |
| 1.424464211 | 1.349294822 | 0.177242288 | 0.574162771 |
| 0.689608422 | -1.349164638 | 0.17728409 | 0.574210193 |
| 0.644407848 | 1.349135865 | 0.17729333 | 0.574210193 |

| | | | |
|---|---|---|---|
| 1.36623905 | 1.349053688 | 0.177319722 | 0.574210193 |
| 0.383266207 | -1.349031956 | 0.177326702 | 0.574210193 |
| 0.266464651 | -1.349014614 | 0.177332272 | 0.574210193 |
| 1.423072426 | -1.348985373 | 0.177341664 | 0.574210193 |
| 0.360983302 | -1.348900319 | 0.177368986 | 0.574252924 |
| 0.163139497 | 1.348768895 | 0.177411209 | 0.57434389 |
| 1.424931 | 1.348720456 | 0.177426773 | 0.574348544 |
| 0.137783112 | -1.348521102 | 0.177490838 | 0.574510189 |
| 0.145530404 | 1.348378569 | 0.177536653 | 0.574612741 |
| 0.224885285 | 1.348218138 | 0.177588233 | 0.574692875 |
| 0.575444647 | 1.348189491 | 0.177597444 | 0.574692875 |
| 0.450972684 | 1.348169672 | 0.177603817 | 0.574692875 |
| 0.657474181 | 1.347915174 | 0.177685667 | 0.574911973 |
| 0.159983333 | -1.347689701 | 0.177758206 | 0.574994295 |
| 2.466781338 | 1.347679534 | 0.177761478 | 0.574994295 |
| 0.378761675 | 1.34764523 | 0.177772516 | 0.574994295 |
| 0.522309863 | 1.347625751 | 0.177778784 | 0.574994295 |
| 0.243237514 | 1.347616312 | 0.177781821 | 0.574994295 |
| 0.145486201 | 1.347543636 | 0.17780521 | 0.575024198 |
| 0.085675533 | 1.347461913 | 0.177831512 | 0.57503599 |
| 0.348780996 | -1.34744442 | 0.177837143 | 0.57503599 |
| 1.050025038 | 1.347249975 | 0.177899738 | 0.575192646 |
| 1.966260017 | -1.347170428 | 0.17792535 | 0.575229713 |
| 0.20230085 | 1.346984807 | 0.177985126 | 0.575346729 |
| 0.361990244 | -1.346907062 | 0.178010167 | 0.575346729 |
| 0.553831992 | 1.346859328 | 0.178025543 | 0.575346729 |
| 0.766846586 | -1.346838558 | 0.178032233 | 0.575346729 |
| 0.365460671 | -1.346838356 | 0.178032299 | 0.575346729 |
| 2.44055514 | -1.346765553 | 0.178055752 | 0.57537679 |
| 0.586704569 | -1.346692855 | 0.178079174 | 0.575401604 |
| 0.237630919 | -1.346594967 | 0.178110716 | 0.575401604 |
| 0.386346565 | -1.346566655 | 0.17811984 | 0.575401604 |
| 1.579203511 | -1.346553895 | 0.178123952 | 0.575401604 |
| 0.171506421 | -1.346522118 | 0.178134192 | 0.575401604 |
| 0.319066808 | 1.346295451 | 0.178207252 | 0.575564863 |
| 0.108979284 | 1.346235779 | 0.17822649 | 0.575564863 |
| 1.381091067 | -1.346233567 | 0.178227203 | 0.575564863 |
| 0.343815574 | -1.345937602 | 0.178322641 | 0.575827332 |
| 0.319063152 | -1.345803001 | 0.178366057 | 0.575921788 |
| 0.236392808 | -1.345659014 | 0.17841251 | 0.576026034 |
| 0.081453837 | 1.34545 | 0.178479958 | 0.576082243 |
| 0.292543398 | 1.345425101 | 0.178487994 | 0.576082243 |
| 0.258674273 | 1.345369526 | 0.178505931 | 0.576082243 |
| 0.495650254 | -1.345360823 | 0.17850874 | 0.576082243 |
| 1.104344045 | -1.345318521 | 0.178522395 | 0.576082243 |

| | | | |
|---|---|---|---|
| 0.371458617 | -1.345306308 | 0.178526337 | 0.576082243 |
| 0.124762158 | -1.345297741 | 0.178529103 | 0.576082243 |
| 1.884466694 | 1.345223043 | 0.178553217 | 0.576114332 |
| 0.179873103 | -1.344934245 | 0.17864647 | 0.576360823 |
| 0.113613088 | -1.34489866 | 0.178657963 | 0.576360823 |
| 0.560894961 | -1.344841564 | 0.178676405 | 0.576374584 |
| 0.984862111 | 1.344771836 | 0.178698928 | 0.576401509 |
| 0.077439977 | 1.344688631 | 0.178725808 | 0.576442479 |
| 1.078130287 | -1.344125309 | 0.178907869 | 0.576917839 |
| 0.292273679 | -1.344095403 | 0.178917539 | 0.576917839 |
| 0.417039846 | -1.344057489 | 0.178929797 | 0.576917839 |
| 0.144095152 | 1.344057013 | 0.178929951 | 0.576917839 |
| 0.40032345 | 1.343988154 | 0.178952218 | 0.576925761 |
| 1.877114881 | -1.343961653 | 0.178960787 | 0.576925761 |
| 2.465786357 | 1.343848727 | 0.178997309 | 0.576997748 |
| 0.087952747 | 1.343667656 | 0.179055881 | 0.577039593 |
| 0.393467918 | -1.343643519 | 0.179063689 | 0.577039593 |
| 0.229382026 | 1.343641815 | 0.179064241 | 0.577039593 |
| 0.333771307 | 1.3436331 | 0.17906706 | 0.577039593 |
| 0.168887886 | -1.343551579 | 0.179093436 | 0.577078851 |
| 0.296278411 | -1.34338798 | 0.179146377 | 0.577203693 |
| 0.190610362 | -1.343334509 | 0.179163683 | 0.577204951 |
| 0.102232128 | 1.343299046 | 0.179175161 | 0.577204951 |
| 1.119656303 | 1.343241535 | 0.179193777 | 0.577219186 |
| 0.345686543 | 1.342895085 | 0.179305948 | 0.577527669 |
| 0.362755518 | 1.34285802 | 0.179317952 | 0.577527669 |
| 0.203696019 | -1.342799049 | 0.179337052 | 0.577543433 |
| 0.420884044 | 1.342674988 | 0.179377237 | 0.577627095 |
| 0.651025714 | 1.342536053 | 0.179422249 | 0.57768972 |
| 0.650276324 | -1.342527248 | 0.179425102 | 0.57768972 |
| 0.262274262 | -1.34222092 | 0.179524375 | 0.577933616 |
| 0.084644987 | 1.342205781 | 0.179529283 | 0.577933616 |
| 0.18715451 | -1.342125763 | 0.179555222 | 0.577971356 |
| 1.992760632 | 1.341956653 | 0.179610051 | 0.577979973 |
| 0.503804469 | 1.341942127 | 0.179614761 | 0.577979973 |
| 0.503804469 | 1.341942127 | 0.179614761 | 0.577979973 |
| 0.503804469 | 1.341942127 | 0.179614761 | 0.577979973 |
| 0.094593232 | 1.341797846 | 0.179661551 | 0.578039642 |
| 0.964086806 | -1.34175535 | 0.179675334 | 0.578039642 |
| 0.192947814 | 1.341753433 | 0.179675955 | 0.578039642 |
| 0.11730012 | 1.341547048 | 0.179742905 | 0.578172905 |
| 0.326212818 | -1.341538066 | 0.179745819 | 0.578172905 |
| 0.213794551 | -1.34147716 | 0.179765581 | 0.578190727 |
| 0.262024766 | 1.341425831 | 0.179782235 | 0.578198555 |
| 0.201828043 | -1.341292722 | 0.179825432 | 0.578291735 |

| | | | |
|---|---|---|---|
| 0.186834457 | -1.341221628 | 0.179848506 | 0.578320196 |
| 1.138244505 | 1.341021214 | 0.179913565 | 0.578483648 |
| 0.531840957 | 1.340884192 | 0.179958055 | 0.578540245 |
| 2.472371389 | 1.340879355 | 0.179959626 | 0.578540245 |
| 0.218110238 | -1.340806323 | 0.179983343 | 0.578570742 |
| 1.095780136 | -1.340448842 | 0.180099466 | 0.578827438 |
| 0.076875965 | -1.340427589 | 0.180106371 | 0.578827438 |
| 0.491448705 | -1.340406813 | 0.180113122 | 0.578827438 |
| 0.841601404 | -1.340385208 | 0.180120142 | 0.578827438 |
| 0.393033234 | 1.340253709 | 0.180162876 | 0.578919007 |
| 0.844853385 | 1.340031018 | 0.180235261 | 0.579105835 |
| 0.51413482 | 1.339937293 | 0.180265732 | 0.579157973 |
| 0.435357881 | -1.339777437 | 0.180317713 | 0.57917703 |
| 0.618148319 | -1.339729677 | 0.180333246 | 0.57917703 |
| 0.207887761 | 1.339699942 | 0.180342916 | 0.57917703 |
| 0.46934445 | 1.339679159 | 0.180349676 | 0.57917703 |
| 0.125595251 | 1.339626594 | 0.180366773 | 0.57917703 |
| 0.09910485 | -1.339620735 | 0.180368679 | 0.57917703 |
| 0.241699648 | -1.339612433 | 0.18037138 | 0.57917703 |
| 0.28371013 | -1.339499492 | 0.18040812 | 0.579249257 |
| 1.083968339 | 1.339421716 | 0.180433424 | 0.579284756 |
| 0.18387464 | -1.339274196 | 0.180481426 | 0.579379679 |
| 0.146617057 | -1.339216123 | 0.180500325 | 0.579379679 |
| 0.263660773 | 1.339176176 | 0.180513326 | 0.579379679 |
| 2.437127498 | -1.339155701 | 0.18051999 | 0.579379679 |
| 0.438856927 | -1.33910338 | 0.18053702 | 0.5793886 |
| 0.447448326 | 1.338990338 | 0.180573818 | 0.579460956 |
| 0.102327143 | 1.338880902 | 0.180609448 | 0.579529551 |
| 0.27574803 | -1.338823737 | 0.180628061 | 0.579543538 |
| 0.475605717 | -1.338660602 | 0.180681188 | 0.579668249 |
| 0.168215322 | -1.33854194 | 0.180719838 | 0.579746503 |
| 0.538927338 | -1.338469289 | 0.180743505 | 0.57977668 |
| 0.078784983 | 1.338338118 | 0.180786241 | 0.579829403 |
| 0.164126442 | 1.338331299 | 0.180788463 | 0.579829403 |
| 0.525862348 | -1.338064276 | 0.180875485 | 0.580058019 |
| 0.235281719 | -1.337929947 | 0.180919274 | 0.580058019 |
| 0.372330463 | -1.337915376 | 0.180924024 | 0.580058019 |
| 0.342658967 | -1.33789538 | 0.180930543 | 0.580058019 |
| 0.215166349 | -1.337860409 | 0.180941945 | 0.580058019 |
| 0.19091537 | -1.337849981 | 0.180945345 | 0.580058019 |
| 0.686303159 | 1.337637976 | 0.181014479 | 0.580166343 |
| 0.241916503 | 1.337636643 | 0.181014913 | 0.580166343 |
| 0.142902517 | -1.337615084 | 0.181021945 | 0.580166343 |
| 0.511693588 | 1.337360933 | 0.18110485 | 0.580386301 |
| 0.226901927 | -1.337258792 | 0.181138177 | 0.580390202 |

| | | | |
|---|---|---|---|
| 0.895975142 | 1.337229231 | 0.181147823 | 0.580390202 |
| 0.084559988 | 1.337225955 | 0.181148892 | 0.580390202 |
| 0.209031931 | -1.337106297 | 0.181187942 | 0.580469573 |
| 0.289045927 | -1.336871523 | 0.181264578 | 0.580669335 |
| 0.161004929 | -1.336620441 | 0.181346563 | 0.580886203 |
| 0.058585681 | 1.336572824 | 0.181362115 | 0.580890252 |
| 1.429415802 | -1.336460164 | 0.181398913 | 0.580948686 |
| 2.69439811 | -1.33642948 | 0.181408936 | 0.580948686 |
| 0.434168437 | -1.336250653 | 0.18146736 | 0.58104557 |
| 0.268758419 | -1.336168839 | 0.181494094 | 0.58104557 |
| 0.119476393 | 1.336119109 | 0.181510345 | 0.58104557 |
| 0.684931239 | -1.336118316 | 0.181510604 | 0.58104557 |
| 0.457731201 | -1.336118193 | 0.181510645 | 0.58104557 |
| 1.050994681 | -1.335999831 | 0.181549329 | 0.581103859 |
| 2.43918576 | 1.33597502 | 0.181557438 | 0.581103859 |
| 0.206628786 | -1.335928793 | 0.181572549 | 0.581106477 |
| 0.417643796 | -1.335601099 | 0.181679691 | 0.581374356 |
| 0.316716204 | 1.335567631 | 0.181690636 | 0.581374356 |
| 0.566265513 | -1.335541606 | 0.181699147 | 0.581374356 |
| 0.200162165 | -1.33547053 | 0.181722394 | 0.581375528 |
| 0.417220458 | 1.335453049 | 0.181728112 | 0.581375528 |
| 0.262644113 | -1.335375702 | 0.181753413 | 0.58137911 |
| 0.243532355 | 1.335270947 | 0.181787684 | 0.58137911 |
| 0.256618943 | 1.335265976 | 0.18178931 | 0.58137911 |
| 0.280596217 | -1.335260567 | 0.18179108 | 0.58137911 |
| 0.094612448 | 1.335122921 | 0.181836119 | 0.58137911 |
| 0.107673015 | 1.335083294 | 0.181849086 | 0.58137911 |
| 0.592246577 | -1.335061972 | 0.181856064 | 0.58137911 |
| 0.370520471 | -1.335041981 | 0.181862607 | 0.58137911 |
| 0.571746329 | 1.335033571 | 0.181865359 | 0.58137911 |
| 0.369633525 | -1.335012594 | 0.181872224 | 0.58137911 |
| 0.561835443 | 1.334953652 | 0.181891516 | 0.581395069 |
| 0.200988564 | -1.334809175 | 0.18193881 | 0.581500521 |
| 0.105457259 | 1.334673743 | 0.181983151 | 0.581596522 |
| 0.33449714 | 1.334600133 | 0.182007254 | 0.581627836 |
| 0.73767102 | -1.334488181 | 0.182043918 | 0.581699277 |
| 0.371564695 | -1.334350823 | 0.182088909 | 0.581797316 |
| 0.729203503 | 1.334253113 | 0.182120918 | 0.581825975 |
| 1.146512493 | -1.334100602 | 0.182170889 | 0.581825975 |
| 0.762077509 | -1.334053803 | 0.182186224 | 0.581825975 |
| 1.443332561 | -1.33403293 | 0.182193065 | 0.581825975 |
| 0.182815875 | 1.33400571 | 0.182201985 | 0.581825975 |
| 0.40303183 | -1.3339716 | 0.182213164 | 0.581825975 |
| 3.304118053 | 1.333960361 | 0.182216848 | 0.581825975 |
| 0.055722957 | -1.333869649 | 0.18224658 | 0.581825975 |

| | | | |
|---|---|---|---|
| 0.841473371 | 1.333867368 | 0.182247328 | 0.581825975 |
| 0.671030245 | -1.333808312 | 0.182266686 | 0.581825975 |
| 0.129337304 | 1.333807576 | 0.182266928 | 0.581825975 |
| 1.069507073 | -1.33379942 | 0.182269601 | 0.581825975 |
| 0.130323051 | 1.333640493 | 0.182321706 | 0.581920481 |
| 0.13230836 | -1.333605643 | 0.182333133 | 0.581920481 |
| 0.342455301 | -1.333527443 | 0.182358776 | 0.581920481 |
| 0.10008531 | 1.333507018 | 0.182365474 | 0.581920481 |
| 0.200434806 | -1.33346011 | 0.182380858 | 0.581920481 |
| 0.197923929 | -1.333447228 | 0.182385083 | 0.581920481 |
| 0.835641576 | 1.333213146 | 0.182461866 | 0.582119787 |
| 0.183720263 | 1.333026456 | 0.182523122 | 0.582254509 |
| 1.176275278 | -1.33299716 | 0.182532736 | 0.582254509 |
| 0.718715554 | 1.332900625 | 0.182564417 | 0.582309883 |
| 0.707368494 | 1.332772911 | 0.182606338 | 0.582397905 |
| 1.060992874 | 1.332726389 | 0.18262161 | 0.582400927 |
| 0.282483216 | -1.332483469 | 0.18270137 | 0.582560776 |
| 0.519958215 | -1.332465348 | 0.182707321 | 0.582560776 |
| 1.018656349 | 1.332399296 | 0.182729013 | 0.582560776 |
| 0.605459456 | -1.332356712 | 0.182742999 | 0.582560776 |
| 0.516855452 | -1.332326893 | 0.182752794 | 0.582560776 |
| 0.51635503 | -1.332311946 | 0.182757703 | 0.582560776 |
| 0.214026949 | -1.332189748 | 0.182797845 | 0.582643051 |
| 0.255115878 | 1.331962732 | 0.182872435 | 0.582835108 |
| 0.34484546 | 1.331711451 | 0.182955025 | 0.583010225 |
| 0.158231088 | -1.3316816 | 0.182964838 | 0.583010225 |
| 0.10540071 | -1.331664686 | 0.182970399 | 0.583010225 |
| 0.643293102 | -1.331346397 | 0.183075058 | 0.583258758 |
| 0.152650795 | 1.331340223 | 0.183077089 | 0.583258758 |
| 0.434900161 | -1.331236423 | 0.18311123 | 0.583261687 |
| 0.99237257 | 1.331233056 | 0.183112338 | 0.583261687 |
| 0.31885169 | 1.331201396 | 0.183122752 | 0.583261687 |
| 0.354631332 | -1.331162978 | 0.18313539 | 0.583261687 |
| 0.052020062 | 1.330909919 | 0.183218653 | 0.583481163 |
| 2.49549761 | 1.330756225 | 0.183269236 | 0.583520527 |
| 0.149551223 | -1.33075428 | 0.183269876 | 0.583520527 |
| 0.070612445 | 1.330741539 | 0.18327407 | 0.583520527 |
| 0.209695939 | 1.330682411 | 0.183293533 | 0.583536799 |
| 0.304637352 | 1.330627619 | 0.18331157 | 0.583548529 |
| 1.630579339 | -1.330557978 | 0.183334497 | 0.583575823 |
| 0.176944083 | 1.330331282 | 0.183409145 | 0.583757264 |
| 0.232146773 | 1.330297672 | 0.183420214 | 0.583757264 |
| 0.3062277 | 1.329922776 | 0.183543716 | 0.584104603 |
| 0.273782022 | 1.329746237 | 0.183601895 | 0.584150773 |
| 0.702235009 | 1.329728851 | 0.183607625 | 0.584150773 |

| | | | |
|---|---|---|---|
| 0.181829136 | -1.329712515 | 0.18361301 | 0.584150773 |
| 0.223000988 | 1.329704372 | 0.183615694 | 0.584150773 |
| 0.702783171 | -1.329459645 | 0.183696371 | 0.584361713 |
| 2.554215785 | 1.329413823 | 0.18371148 | 0.584364055 |
| 0.592134077 | -1.329281505 | 0.183755114 | 0.584433564 |
| 1.041940033 | -1.329228807 | 0.183772494 | 0.584433564 |
| 0.221561511 | -1.329173216 | 0.18379083 | 0.584433564 |
| 0.221561511 | -1.329173216 | 0.18379083 | 0.584433564 |
| 0.637863852 | -1.329089845 | 0.18381833 | 0.5844753 |
| 1.941951121 | -1.328951977 | 0.183863814 | 0.584534321 |
| 0.31237739 | 1.328946425 | 0.183865646 | 0.584534321 |
| 0.33459583 | 1.328823999 | 0.183906043 | 0.584617035 |
| 0.219873392 | 1.328700151 | 0.183946915 | 0.584700916 |
| 0.302967194 | -1.328656897 | 0.183961191 | 0.584700916 |
| 0.726567566 | -1.328431044 | 0.18403575 | 0.584892116 |
| 0.700131436 | -1.328376222 | 0.184053851 | 0.584892116 |
| 0.393186505 | -1.328343957 | 0.184064505 | 0.584892116 |
| 1.400290958 | 1.32823128 | 0.184101714 | 0.584940842 |
| 0.225165113 | -1.328132607 | 0.184134303 | 0.584940842 |
| 0.402777436 | 1.32810535 | 0.184143306 | 0.584940842 |
| 0.136521934 | -1.328101726 | 0.184144503 | 0.584940842 |
| 0.157015914 | -1.328079719 | 0.184151773 | 0.584940842 |
| 0.258133908 | 1.327879236 | 0.184218005 | 0.585105512 |
| 0.669046926 | -1.327747473 | 0.184261545 | 0.585198086 |
| 0.054637657 | 1.327676061 | 0.184285145 | 0.585223065 |
| 0.126650082 | 1.327636568 | 0.184298198 | 0.585223065 |
| 0.355306914 | -1.327478934 | 0.184350304 | 0.585313417 |
| 0.539465595 | 1.327463388 | 0.184355443 | 0.585313417 |
| 0.330253057 | 1.327395533 | 0.184377876 | 0.585338932 |
| 0.245394429 | 1.327296929 | 0.184410479 | 0.585396727 |
| 0.217604817 | 1.327245998 | 0.184427321 | 0.585396971 |
| 0.179445433 | 1.327209615 | 0.184439353 | 0.585396971 |
| 0.417445693 | -1.327129106 | 0.184465979 | 0.585435778 |
| 0.179761599 | 1.327083466 | 0.184481074 | 0.585437989 |
| 0.278464349 | 1.327035485 | 0.184496945 | 0.585442658 |
| 0.376446381 | -1.326980195 | 0.184515234 | 0.585455001 |
| 0.307280368 | -1.326855016 | 0.184556647 | 0.585540707 |
| 1.029969438 | -1.326743709 | 0.184593477 | 0.585611859 |
| 0.206421081 | -1.326614203 | 0.184636335 | 0.585702123 |
| 0.511851962 | -1.326549794 | 0.184657653 | 0.585724049 |
| 0.092029636 | 1.326446089 | 0.184691981 | 0.585787235 |
| 0.383125733 | -1.326294454 | 0.184742183 | 0.585900755 |
| 0.209858753 | 1.326055367 | 0.184821359 | 0.586097346 |
| 0.308271148 | -1.325984074 | 0.184844973 | 0.586097346 |
| 0.182189676 | -1.325976696 | 0.184847417 | 0.586097346 |

| | | | |
| --- | --- | --- | --- |
| 0.164218202 | 1.325907254 | 0.18487042 | 0.586124574 |
| 1.510682052 | -1.325846055 | 0.184890694 | 0.586143146 |
| 0.321308625 | -1.325755736 | 0.184920619 | 0.586192307 |
| 0.223456751 | 1.325149261 | 0.18512165 | 0.58678382 |
| 0.286577774 | -1.325080712 | 0.185144383 | 0.5867916 |
| 0.284998263 | -1.324896571 | 0.185205458 | 0.5867916 |
| 1.450502596 | 1.324880998 | 0.185210624 | 0.5867916 |
| 0.684910924 | 1.324824574 | 0.185229342 | 0.5867916 |
| 1.093502086 | -1.324818926 | 0.185231216 | 0.5867916 |
| 0.276495023 | -1.324813872 | 0.185232893 | 0.5867916 |
| 1.506289052 | -1.324795384 | 0.185239026 | 0.5867916 |
| 0.601972218 | -1.324793764 | 0.185239564 | 0.5867916 |
| 0.669046413 | -1.32468063 | 0.1852771 | 0.586864782 |
| 1.52076553 | -1.324592086 | 0.185306482 | 0.586912126 |
| 1.695894324 | -1.324455505 | 0.185351811 | 0.586972138 |
| 0.186899201 | 1.324396829 | 0.185371287 | 0.586972138 |
| 0.523805087 | 1.324376807 | 0.185377933 | 0.586972138 |
| 1.156232932 | 1.324361009 | 0.185383177 | 0.586972138 |
| 0.155181955 | 1.324279754 | 0.185410152 | 0.587011833 |
| 0.399717313 | -1.32419923 | 0.185436887 | 0.587050762 |
| 0.183038146 | -1.324112687 | 0.185465623 | 0.58709602 |
| 1.859377031 | 1.324004674 | 0.185501492 | 0.587155525 |
| 0.505649591 | 1.323969112 | 0.185513303 | 0.587155525 |
| 0.489283134 | -1.323904834 | 0.185534653 | 0.587177388 |
| 0.193495952 | 1.323741097 | 0.185589045 | 0.587264708 |
| 0.396020238 | -1.323692966 | 0.185605035 | 0.587264708 |
| 0.66403009 | 1.323614232 | 0.185631196 | 0.587264708 |
| 2.404749913 | 1.323572897 | 0.185644931 | 0.587264708 |
| 0.367462282 | 1.323568004 | 0.185646557 | 0.587264708 |
| 0.288728788 | 1.323560931 | 0.185648908 | 0.587264708 |
| 0.132666861 | 1.323430545 | 0.18569224 | 0.587333098 |
| 2.427227737 | 1.323408944 | 0.185699419 | 0.587333098 |
| 0.321603696 | -1.323254769 | 0.185750668 | 0.58744949 |
| 0.171182279 | -1.323030959 | 0.185825083 | 0.587639123 |
| 0.214908525 | -1.322947131 | 0.18585296 | 0.587681572 |
| 0.066644796 | 1.322494568 | 0.186003517 | 0.588105983 |
| 0.42045878 | 1.3224362 | 0.186022941 | 0.588105983 |
| 0.268102913 | -1.322385848 | 0.186039699 | 0.588105983 |
| 0.487834436 | -1.322369807 | 0.186045038 | 0.588105983 |
| 0.433215041 | -1.322301541 | 0.18606776 | 0.588132083 |
| 0.334625853 | -1.322018274 | 0.186162066 | 0.588384428 |
| 1.449077833 | -1.321795097 | 0.186236392 | 0.588573588 |
| 0.358846496 | -1.321723972 | 0.186260083 | 0.588600001 |
| 0.521563732 | 1.321683087 | 0.186273703 | 0.588600001 |
| 0.46554984 | -1.321547857 | 0.186318756 | 0.58862226 |

| | | | |
|---|---|---|---|
| 2.369220476 | -1.3215372 | 0.186322307 | 0.58862226 |
| 1.556026079 | -1.321531582 | 0.186324179 | 0.58862226 |
| 0.748997537 | -1.321357555 | 0.186382172 | 0.588759718 |
| 0.394994695 | -1.321291224 | 0.186404279 | 0.588783808 |
| 0.416427183 | -1.321103267 | 0.186466934 | 0.588935959 |
| 0.326774063 | -1.320821383 | 0.186560928 | 0.589187061 |
| 0.233980209 | 1.320463 | 0.186680482 | 0.589518837 |
| 0.289001833 | -1.32036738 | 0.186712389 | 0.589573805 |
| 0.227424835 | -1.320270771 | 0.186744631 | 0.58962982 |
| 0.250324926 | -1.320181321 | 0.186774487 | 0.589678295 |
| 0.582846607 | -1.320038658 | 0.186822111 | 0.589767796 |
| 0.70097252 | -1.320009499 | 0.186831846 | 0.589767796 |
| 0.149506864 | -1.319926426 | 0.186859584 | 0.589809561 |
| 0.150445168 | 1.319834891 | 0.18689015 | 0.589821105 |
| 3.107255411 | 1.31978787 | 0.186905852 | 0.589821105 |
| 0.1600644 | 1.319750452 | 0.186918349 | 0.589821105 |
| 1.940298531 | 1.319741711 | 0.186921269 | 0.589821105 |
| 0.189722426 | -1.31967554 | 0.18694337 | 0.589832765 |
| 0.626481963 | 1.319643781 | 0.186953978 | 0.589832765 |
| 0.499749303 | -1.319589691 | 0.186972047 | 0.589844 |
| 0.586724447 | 1.319493567 | 0.187004159 | 0.589899536 |
| 0.524181331 | -1.319304386 | 0.187067372 | 0.590053158 |
| 0.252792169 | -1.319174085 | 0.18711092 | 0.590144735 |
| 0.489744505 | -1.319080069 | 0.187142346 | 0.590166014 |
| 0.205080963 | -1.319067051 | 0.187146697 | 0.590166014 |
| 0.285742429 | -1.318933981 | 0.187191185 | 0.590225033 |
| 0.323907461 | -1.318924225 | 0.187194446 | 0.590225033 |
| 0.155227476 | -1.318870364 | 0.187212455 | 0.590236043 |
| 0.250168492 | 1.318555897 | 0.187317626 | 0.590453184 |
| 1.169295421 | -1.318538703 | 0.187323378 | 0.590453184 |
| 0.402480886 | -1.31849999 | 0.187336329 | 0.590453184 |
| 0.373029939 | -1.318453618 | 0.187351842 | 0.590453184 |
| 0.238488008 | -1.318415265 | 0.187364674 | 0.590453184 |
| 0.2517802 | -1.318386847 | 0.187374182 | 0.590453184 |
| 0.142658088 | 1.318360534 | 0.187382986 | 0.590453184 |
| 1.46042942 | -1.31785654 | 0.187551677 | 0.590904927 |
| 0.31297181 | -1.317843733 | 0.187555965 | 0.590904927 |
| 0.179371782 | 1.317801968 | 0.187569949 | 0.590904927 |
| 1.127972764 | 1.317721473 | 0.187596904 | 0.590944054 |
| 0.310623323 | -1.317666194 | 0.187615416 | 0.590956584 |
| 0.487788741 | 1.31756676 | 0.187648719 | 0.590984233 |
| 0.53355528 | -1.317553188 | 0.187653265 | 0.590984233 |
| 1.099589008 | 1.317423855 | 0.187696589 | 0.591059394 |
| 0.551597664 | -1.317395151 | 0.187706205 | 0.591059394 |
| 0.079799327 | 1.317248196 | 0.187755444 | 0.591168653 |

| | | | |
|---|---|---|---|
| 0.403886108 | -1.317077465 | 0.18781266 | 0.591266542 |
| 0.500835263 | -1.31706864 | 0.187815618 | 0.591266542 |
| 1.933409601 | 1.316995905 | 0.187839997 | 0.591297507 |
| 1.431801971 | 1.316911701 | 0.187868224 | 0.591340578 |
| 0.217279125 | -1.316766465 | 0.187916917 | 0.5914108 |
| 0.829519533 | 1.316758387 | 0.187919625 | 0.5914108 |
| 0.552134331 | -1.316537668 | 0.187993644 | 0.591597955 |
| 0.345578316 | -1.31635229 | 0.188055828 | 0.591709169 |
| 0.613735149 | -1.316345543 | 0.188058091 | 0.591709169 |
| 0.166431784 | 1.316226294 | 0.188098101 | 0.591789258 |
| 0.164464023 | 1.316170566 | 0.1881168 | 0.591802296 |
| 0.349072359 | 1.31611173 | 0.188136544 | 0.591818617 |
| 1.439809493 | -1.315827039 | 0.188232102 | 0.592070461 |
| 0.096446982 | 1.31578639 | 0.188245748 | 0.592070461 |
| 0.521150604 | 1.31570537 | 0.188272951 | 0.592070461 |
| 0.272281714 | -1.315699704 | 0.188274853 | 0.592070461 |
| 0.376593975 | 1.315642212 | 0.188294159 | 0.592085375 |
| 0.477974435 | 1.315320003 | 0.188402378 | 0.592379854 |
| 0.380298823 | -1.31516774 | 0.188453535 | 0.592492909 |
| 0.456811008 | 1.315120304 | 0.188469474 | 0.592492909 |
| 0.249785686 | 1.315082872 | 0.188482052 | 0.592492909 |
| 0.155065142 | 1.31494152 | 0.188529557 | 0.592596424 |
| 1.318099818 | 1.31484056 | 0.188563493 | 0.592657274 |
| 2.095932185 | 1.31478553 | 0.188581992 | 0.592659599 |
| 0.313786793 | -1.314751637 | 0.188593386 | 0.592659599 |
| 0.089387271 | 1.314569168 | 0.188654738 | 0.592806579 |
| 1.466162007 | 1.314415479 | 0.188706424 | 0.592923168 |
| 0.360551074 | 1.314240696 | 0.188765217 | 0.593062067 |
| 0.639082881 | -1.31377578 | 0.188921671 | 0.593496997 |
| 0.495345965 | -1.31372909 | 0.188937388 | 0.593496997 |
| 0.377007049 | -1.313699222 | 0.188947443 | 0.593496997 |
| 1.923668189 | -1.313557086 | 0.188995298 | 0.593601456 |
| 0.205041109 | -1.313320057 | 0.189075123 | 0.593779011 |
| 1.053211179 | 1.313302495 | 0.189081038 | 0.593779011 |
| 0.438787995 | 1.313235507 | 0.189103603 | 0.593804007 |
| 0.153704341 | -1.313191454 | 0.189118443 | 0.593804746 |
| 0.431759903 | 1.312946448 | 0.189200994 | 0.593897856 |
| 0.303002998 | -1.31294165 | 0.189202611 | 0.593897856 |
| 0.281997154 | 1.312930167 | 0.189206481 | 0.593897856 |
| 0.757607807 | -1.312930033 | 0.189206526 | 0.593897856 |
| 2.487189136 | 1.312865357 | 0.189228322 | 0.59392042 |
| 0.780325134 | -1.312794363 | 0.18925225 | 0.593949671 |
| 1.191982266 | -1.312565909 | 0.189329263 | 0.594141542 |
| 0.527528849 | 1.312526316 | 0.189342613 | 0.594141542 |
| 0.731336051 | 1.312175032 | 0.189461084 | 0.594455774 |

| | | | |
|---|---|---|---|
| 0.625673184 | 1.312138077 | 0.189473551 | 0.594455774 |
| 0.373113413 | 1.312099348 | 0.189486616 | 0.594455774 |
| 0.29556898 | -1.311972245 | 0.1895295 | 0.594526438 |
| 0.45321375 | 1.31194591 | 0.189538386 | 0.594526438 |
| 0.672179883 | -1.311645074 | 0.189639917 | 0.594765836 |
| 0.221012338 | 1.311633085 | 0.189643964 | 0.594765836 |
| 1.9878586 | -1.311225649 | 0.189781539 | 0.595151394 |
| 0.423888604 | -1.311098626 | 0.189824445 | 0.595214502 |
| 0.111629699 | 1.311079392 | 0.189830942 | 0.595214502 |
| 0.292762441 | -1.310836694 | 0.189912943 | 0.595383143 |
| 0.195644195 | -1.310833523 | 0.189914014 | 0.595383143 |
| 0.497406688 | 1.310685607 | 0.189964003 | 0.595470329 |
| 0.370249121 | -1.31063316 | 0.189981731 | 0.595470329 |
| 0.092425595 | 1.310621234 | 0.189985762 | 0.595470329 |
| 0.40812521 | 1.310569462 | 0.190003262 | 0.595479275 |
| 0.676367164 | -1.310357266 | 0.190075003 | 0.595658199 |
| 0.136458305 | -1.310245869 | 0.190112673 | 0.595692786 |
| 0.513333994 | -1.310207283 | 0.190125723 | 0.595692786 |
| 0.464926905 | -1.310194654 | 0.190129994 | 0.595692786 |
| 0.466805179 | 1.309957731 | 0.190210135 | 0.595814309 |
| 0.128683839 | 1.309927191 | 0.190220467 | 0.595814309 |
| 0.116223714 | 1.309926315 | 0.190220764 | 0.595814309 |
| 0.082650435 | 1.30987016 | 0.190239763 | 0.595814309 |
| 0.21205842 | -1.309863395 | 0.190242052 | 0.595814309 |
| 0.273935787 | -1.309748787 | 0.190280833 | 0.595889865 |
| 1.531236757 | -1.30960762 | 0.190328609 | 0.595993577 |
| 0.142671545 | 1.309335276 | 0.190420805 | 0.596176567 |
| 0.245277933 | 1.309329576 | 0.190422735 | 0.596176567 |
| 0.36986277 | 1.30930506 | 0.190431036 | 0.596176567 |
| 0.127675496 | 1.309088694 | 0.190504308 | 0.596360038 |
| 0.647542774 | -1.308934057 | 0.190556689 | 0.596413689 |
| 0.396677135 | -1.308919243 | 0.190561707 | 0.596413689 |
| 0.302748765 | -1.308908184 | 0.190565454 | 0.596413689 |
| 0.563971091 | -1.30865274 | 0.190652007 | 0.596548518 |
| 0.193469985 | 1.308591825 | 0.190672652 | 0.596548518 |
| 1.398504278 | -1.308551846 | 0.190686202 | 0.596548518 |
| 1.956202844 | -1.308534892 | 0.190691948 | 0.596548518 |
| 0.222720375 | -1.308515661 | 0.190698466 | 0.596548518 |
| 0.455929735 | -1.30847577 | 0.190711988 | 0.596548518 |
| 0.175904691 | 1.308462578 | 0.190716459 | 0.596548518 |
| 0.225212847 | -1.308434689 | 0.190725913 | 0.596548518 |
| 0.123537103 | 1.308166919 | 0.1908167 | 0.596743553 |
| 0.995427902 | 1.308164195 | 0.190817623 | 0.596743553 |
| 0.132637953 | 1.308067934 | 0.190850269 | 0.59679974 |
| 0.241083431 | 1.307809197 | 0.190938034 | 0.59702827 |

| | | | |
|---|---|---|---|
| 0.134327389 | -1.307725168 | 0.190966544 | 0.597031775 |
| 0.179109335 | 1.307719333 | 0.190968524 | 0.597031775 |
| 0.323957431 | 1.307588876 | 0.191012792 | 0.597124258 |
| 0.297901202 | 1.307524521 | 0.191034632 | 0.59714662 |
| 0.203649103 | 1.307444233 | 0.191061883 | 0.597185889 |
| 0.289289498 | -1.307170318 | 0.191154874 | 0.597430614 |
| 1.188990052 | -1.307056766 | 0.191193433 | 0.597480058 |
| 0.385788597 | -1.307027596 | 0.19120334 | 0.597480058 |
| 0.800238251 | -1.30699391 | 0.19121478 | 0.597480058 |
| 0.102107825 | 1.306780732 | 0.191287191 | 0.597660386 |
| 0.244354943 | -1.306706834 | 0.191312297 | 0.597692897 |
| 0.473373958 | 1.306608147 | 0.191345828 | 0.597718264 |
| 0.290723283 | 1.30656736 | 0.191359688 | 0.597718264 |
| 0.172026364 | -1.30654672 | 0.191366702 | 0.597718264 |
| 0.619165264 | 1.306435912 | 0.19140436 | 0.597718264 |
| 0.764877599 | 1.306414803 | 0.191411534 | 0.597718264 |
| 2.45365931 | 1.306405145 | 0.191414817 | 0.597718264 |
| 1.217667241 | -1.306344576 | 0.191435404 | 0.597718264 |
| 0.621082623 | -1.306336866 | 0.191438025 | 0.597718264 |
| 0.806487484 | -1.30623026 | 0.191474265 | 0.597739779 |
| 0.283470522 | -1.306222045 | 0.191477058 | 0.597739779 |
| 0.556754634 | 1.306177215 | 0.191492299 | 0.597739779 |
| 0.235856215 | 1.306143616 | 0.191503723 | 0.597739779 |
| 1.310312484 | -1.305965997 | 0.191564121 | 0.597882401 |
| 0.342836715 | 1.305872152 | 0.191596038 | 0.597936116 |
| 0.989307301 | 1.305764446 | 0.191632674 | 0.597961377 |
| 0.577698378 | -1.305752009 | 0.191636905 | 0.597961377 |
| 0.129601517 | -1.305718648 | 0.191648254 | 0.597961377 |
| 0.40286106 | -1.30555424 | 0.19170419 | 0.598090007 |
| 0.638512034 | 1.305471341 | 0.1917324 | 0.598132119 |
| 1.28957197 | 1.30532769 | 0.191781289 | 0.598238734 |
| 0.186002699 | 1.30518932 | 0.19182839 | 0.598339753 |
| 0.094373116 | -1.304714201 | 0.191990184 | 0.598798473 |
| 0.100397 | -1.304622488 | 0.192021427 | 0.598809765 |
| 0.73787329 | -1.304617107 | 0.19202326 | 0.598809765 |
| 0.161513412 | -1.304508152 | 0.192060382 | 0.598846963 |
| 0.137500249 | -1.304454489 | 0.192078667 | 0.598846963 |
| 0.371119883 | 1.30445241 | 0.192079376 | 0.598846963 |
| 0.085961413 | -1.304301665 | 0.192130748 | 0.598961198 |
| 0.094416575 | 1.304197152 | 0.192166371 | 0.598989427 |
| 1.03337031 | -1.304154264 | 0.19218099 | 0.598989427 |
| 0.077510009 | 1.304145435 | 0.192184 | 0.598989427 |
| 0.560331064 | -1.30404589 | 0.192217936 | 0.599022633 |
| 1.09937955 | 1.304005208 | 0.192231807 | 0.599022633 |
| 0.662197655 | -1.303971056 | 0.192243451 | 0.599022633 |

| | | | |
|---|---|---|---|
| 0.665059082 | -1.30391006 | 0.19226425 | 0.599022633 |
| 1.437697843 | 1.303898123 | 0.19226832 | 0.599022633 |
| 3.137252516 | 1.303806267 | 0.192299645 | 0.599074322 |
| 0.379379596 | -1.303747138 | 0.192319812 | 0.599091243 |
| 2.497398392 | -1.303664992 | 0.192347831 | 0.599127083 |
| 1.425983559 | 1.303627004 | 0.192360789 | 0.599127083 |
| 1.506092355 | -1.303290544 | 0.192475588 | 0.599341611 |
| 0.18031635 | 1.303289775 | 0.192475851 | 0.599341611 |
| 0.692251753 | -1.303261654 | 0.192485448 | 0.599341611 |
| 0.315568528 | -1.303248876 | 0.192489809 | 0.599341611 |
| 0.44100257 | 1.303200224 | 0.192506414 | 0.599341611 |
| 0.16693902 | 1.303165947 | 0.192518113 | 0.599341611 |
| 0.092205101 | -1.303046908 | 0.192558748 | 0.599363972 |
| 0.177850131 | 1.303040981 | 0.192560771 | 0.599363972 |
| 0.246275505 | -1.303014663 | 0.192569756 | 0.599363972 |
| 0.582973635 | -1.302972172 | 0.192584262 | 0.599363972 |
| 0.147768809 | 1.302800238 | 0.19264297 | 0.599498552 |
| 0.457127844 | 1.30275917 | 0.192656994 | 0.599498552 |
| 0.246349422 | 1.302495001 | 0.192747226 | 0.599733428 |
| 1.014123472 | 1.30243903 | 0.192766348 | 0.599747028 |
| 0.214186807 | -1.301932409 | 0.192939492 | 0.600239795 |
| 0.406848409 | 1.30155915 | 0.193067132 | 0.600574241 |
| 0.40455317 | -1.301531649 | 0.193076539 | 0.600574241 |
| 0.415417982 | -1.301432169 | 0.193110568 | 0.600634141 |
| 0.1656253 | -1.301217481 | 0.193184023 | 0.600816647 |
| 0.34410132 | 1.301018847 | 0.193252004 | 0.600982099 |
| 0.078269535 | -1.300934454 | 0.193280892 | 0.601025965 |
| 0.630700876 | -1.300842088 | 0.193312512 | 0.601045277 |
| 0.100074862 | -1.30082995 | 0.193316668 | 0.601045277 |
| 0.800902356 | -1.300747701 | 0.193344829 | 0.601076751 |
| 0.206399959 | 1.300682271 | 0.193367233 | 0.601076751 |
| 0.997592521 | -1.300670856 | 0.193371142 | 0.601076751 |
| 0.258934427 | 1.300607677 | 0.193392778 | 0.601080019 |
| 0.259567476 | -1.30053936 | 0.193416175 | 0.601080019 |
| 0.150688261 | 1.30053828 | 0.193416545 | 0.601080019 |
| 0.453345634 | -1.300394263 | 0.193465875 | 0.601166625 |
| 0.580086673 | 1.300349181 | 0.193481319 | 0.601166625 |
| 0.404720638 | 1.300327429 | 0.193488771 | 0.601166625 |
| 0.449766857 | -1.300249396 | 0.193515506 | 0.601186177 |
| 1.076024567 | 1.300210302 | 0.193528901 | 0.601186177 |
| 1.638594052 | 1.30013902 | 0.193553326 | 0.601186177 |
| 0.104752403 | -1.300136442 | 0.19355421 | 0.601186177 |
| 0.399970167 | -1.299931892 | 0.193624313 | 0.601325217 |
| 0.55060604 | -1.299919521 | 0.193628554 | 0.601325217 |
| 0.621035457 | 1.299867285 | 0.193646459 | 0.6013269 |

| | | | |
|---|---|---|---|
| 0.850131294 | -1.29983165 | 0.193658675 | 0.6013269 |
| 1.447313371 | -1.29972494 | 0.193695259 | 0.601394567 |
| 0.588947423 | 1.299569683 | 0.193748496 | 0.601488979 |
| 0.199918683 | -1.299549974 | 0.193755255 | 0.601488979 |
| 0.576025891 | -1.299467351 | 0.193783591 | 0.601531016 |
| 1.597477799 | -1.299208599 | 0.193872351 | 0.601734489 |
| 0.253818241 | 1.299162279 | 0.193888244 | 0.601734489 |
| 1.109385198 | 1.299072785 | 0.193918952 | 0.601734489 |
| 1.534435529 | 1.299068835 | 0.193920307 | 0.601734489 |
| 0.289603004 | 1.299060581 | 0.19392314 | 0.601734489 |
| 0.506158856 | -1.299005533 | 0.19394203 | 0.601747182 |
| 0.974210763 | -1.298942517 | 0.193963657 | 0.601768361 |
| 0.0757903 | 1.298669924 | 0.19405723 | 0.602004578 |
| 0.283136151 | 1.298634453 | 0.194069408 | 0.602004578 |
| 1.049531226 | -1.29858088 | 0.194087803 | 0.602015708 |
| 0.584184136 | -1.298294513 | 0.194186151 | 0.602185686 |
| 1.022211883 | -1.298200279 | 0.194218522 | 0.602185686 |
| 0.201076902 | 1.298196225 | 0.194219915 | 0.602185686 |
| 0.209423302 | 1.298171893 | 0.194228274 | 0.602185686 |
| 0.350315658 | 1.298125161 | 0.19424433 | 0.602185686 |
| 0.371743824 | 1.298108921 | 0.194249909 | 0.602185686 |
| 0.18929368 | 1.298068843 | 0.19426368 | 0.602185686 |
| 1.002980236 | 1.2980385 | 0.194274105 | 0.602185686 |
| 0.438628349 | -1.298033271 | 0.194275902 | 0.602185686 |
| 0.461559267 | 1.297890665 | 0.194324908 | 0.60219543 |
| 0.349098869 | -1.297890128 | 0.194325093 | 0.60219543 |
| 0.151469773 | -1.297838483 | 0.194342843 | 0.60219543 |
| 0.66303663 | -1.297820343 | 0.194349077 | 0.60219543 |
| 1.922788089 | -1.297768328 | 0.194366956 | 0.60219543 |
| 1.441120735 | -1.297758777 | 0.194370239 | 0.60219543 |
| 0.083669671 | 1.297722455 | 0.194382725 | 0.60219543 |
| 0.099984427 | 1.297635843 | 0.194412499 | 0.602241782 |
| 0.101824797 | 1.297553567 | 0.194440787 | 0.602283521 |
| 1.476907504 | -1.297473772 | 0.194468224 | 0.602294199 |
| 0.21392465 | 1.297457378 | 0.194473861 | 0.602294199 |
| 0.199712224 | 1.29734071 | 0.194513983 | 0.602372573 |
| 1.607595821 | -1.297175501 | 0.194570808 | 0.60250266 |
| 0.210687789 | -1.296957241 | 0.194645899 | 0.602655514 |
| 0.622043704 | 1.296909867 | 0.194662201 | 0.602655514 |
| 0.207278636 | -1.296857485 | 0.194680227 | 0.602655514 |
| 0.359802298 | 1.296825623 | 0.194691192 | 0.602655514 |
| 1.304000158 | -1.296816641 | 0.194694283 | 0.602655514 |
| 0.1045817 | 1.296742731 | 0.194719721 | 0.602688371 |
| 2.511714715 | -1.296606474 | 0.194766624 | 0.602781028 |
| 0.143202679 | -1.296559888 | 0.194782662 | 0.602781028 |

| | | | |
|---|---|---|---|
| 0.351529822 | -1.296526562 | 0.194794135 | 0.602781028 |
| 0.440850008 | 1.296399991 | 0.194837715 | 0.602854632 |
| 0.191217326 | 1.296371357 | 0.194847575 | 0.602854632 |
| 0.756525739 | 1.296118045 | 0.194934819 | 0.603076091 |
| 0.228046815 | -1.296077405 | 0.194948819 | 0.603076091 |
| 0.406186061 | 1.295924593 | 0.195001465 | 0.603112678 |
| 0.363572645 | -1.295901238 | 0.195009513 | 0.603112678 |
| 0.399341126 | 1.295898663 | 0.1950104 | 0.603112678 |
| 0.235270195 | -1.295870859 | 0.195019981 | 0.603112678 |
| 0.066711882 | 1.295686661 | 0.195083459 | 0.603263102 |
| 0.113227715 | -1.29555249 | 0.195129706 | 0.603360225 |
| 0.158542987 | -1.295135155 | 0.195273609 | 0.603759271 |
| 0.487041021 | -1.294856125 | 0.195369866 | 0.604010951 |
| 0.223225576 | -1.294786206 | 0.195393992 | 0.604039607 |
| 0.080606895 | 1.294723834 | 0.195415515 | 0.604060215 |
| 0.178986215 | 1.294409885 | 0.195523878 | 0.604349234 |
| 0.587179694 | 1.294131961 | 0.195619843 | 0.604599893 |
| 1.962609226 | -1.293982169 | 0.19567158 | 0.604675958 |
| 0.255907429 | -1.293974587 | 0.195674199 | 0.604675958 |
| 0.318909187 | -1.293923109 | 0.195691981 | 0.60468495 |
| 0.343068019 | -1.293836144 | 0.195722025 | 0.60471432 |
| 0.425553579 | -1.293792827 | 0.195736991 | 0.60471432 |
| 0.302693658 | 1.293766447 | 0.195746106 | 0.60471432 |
| 1.032980253 | 1.29363371 | 0.195791973 | 0.604724847 |
| 0.14794655 | 1.293586772 | 0.195808194 | 0.604724847 |
| 0.641397195 | -1.293575195 | 0.195812195 | 0.604724847 |
| 1.907299066 | 1.293573483 | 0.195812787 | 0.604724847 |
| 0.133834261 | 1.293541384 | 0.19582388 | 0.604724847 |
| 0.107971738 | 1.293412184 | 0.195868538 | 0.604771263 |
| 0.08517834 | 1.293411832 | 0.19586866 | 0.604771263 |
| 0.369087935 | -1.29317076 | 0.195952006 | 0.604982661 |
| 1.15870992 | -1.293058963 | 0.195990667 | 0.605032281 |
| 0.394063421 | 1.292983091 | 0.196016907 | 0.605032281 |
| 0.232878443 | 1.292945897 | 0.196029772 | 0.605032281 |
| 1.531992618 | 1.2929105 | 0.196042016 | 0.605032281 |
| 0.489019111 | -1.292909149 | 0.196042483 | 0.605032281 |
| 1.158698686 | 1.292502943 | 0.196183028 | 0.605384841 |
| 0.466036666 | 1.292452037 | 0.196200646 | 0.605384841 |
| 0.234083407 | 1.292446269 | 0.196202642 | 0.605384841 |
| 2.438887483 | 1.292391667 | 0.196221541 | 0.605384841 |
| 0.213058756 | -1.292363856 | 0.196231168 | 0.605384841 |
| 0.668780829 | 1.292025218 | 0.196348412 | 0.605700586 |
| 0.276954739 | 1.29184545 | 0.196410672 | 0.605846681 |
| 0.255302297 | 1.29172789 | 0.196451395 | 0.605875786 |
| 0.609878685 | -1.291694854 | 0.19646284 | 0.605875786 |

| | | | |
|---|---|---|---|
| 0.251149902 | -1.291560132 | 0.196509518 | 0.605875786 |
| 0.251149902 | -1.291560132 | 0.196509518 | 0.605875786 |
| 0.251149902 | -1.291560132 | 0.196509518 | 0.605875786 |
| 0.251149902 | -1.291560132 | 0.196509518 | 0.605875786 |
| 0.300641068 | 1.291502466 | 0.1965295 | 0.605891449 |
| 0.487753388 | -1.29113647 | 0.19665636 | 0.606236582 |
| 0.672747359 | -1.291029055 | 0.196693603 | 0.606305421 |
| 0.901358602 | 1.290933395 | 0.196726774 | 0.606357483 |
| 1.090671567 | -1.290894336 | 0.19674032 | 0.606357483 |
| 0.159979922 | 1.290619087 | 0.196835794 | 0.606605755 |
| 0.166898481 | -1.290247911 | 0.196964596 | 0.606929293 |
| 0.554961741 | 1.290230516 | 0.196970634 | 0.606929293 |
| 0.39327335 | -1.290133889 | 0.197004175 | 0.606986644 |
| 0.352657073 | 1.290081 | 0.197022536 | 0.606997217 |
| 0.218360223 | -1.289726882 | 0.197145502 | 0.607330038 |
| 1.954828256 | -1.289597125 | 0.197190575 | 0.607347671 |
| 0.336038465 | 1.289588158 | 0.197193689 | 0.607347671 |
| 0.196178595 | -1.289520145 | 0.197217317 | 0.607347671 |
| 2.013448592 | -1.289449496 | 0.197241863 | 0.607347671 |
| 0.254657585 | 1.289429854 | 0.197248688 | 0.607347671 |
| 0.177613059 | 1.289413967 | 0.197254208 | 0.607347671 |
| 0.450071235 | -1.289409409 | 0.197255792 | 0.607347671 |
| 0.642271391 | 1.289348093 | 0.197277098 | 0.607367277 |
| 1.039774978 | 1.289274181 | 0.197302784 | 0.607400362 |
| 0.379531561 | -1.289016022 | 0.197392517 | 0.607630335 |
| 0.329094865 | 1.28897328 | 0.197407376 | 0.607630335 |
| 0.057246593 | -1.28887934 | 0.197440038 | 0.607684864 |
| 0.157922592 | 1.288739112 | 0.1974888 | 0.607774644 |
| 0.099071114 | 1.288709483 | 0.197499104 | 0.607774644 |
| 0.156348554 | 1.288654206 | 0.197518329 | 0.607787803 |
| 0.282847276 | 1.28859225 | 0.197539879 | 0.607788664 |
| 0.144860106 | -1.288567446 | 0.197548507 | 0.607788664 |
| 0.276785492 | 1.28831572 | 0.197636083 | 0.608012097 |
| 0.323443346 | -1.288114856 | 0.197705985 | 0.608181125 |
| 0.084588878 | 1.287898464 | 0.19778131 | 0.608366812 |
| 1.105408899 | 1.28784542 | 0.197799778 | 0.608377591 |
| 0.50640543 | -1.287637365 | 0.197872226 | 0.60853894 |
| 0.272913499 | -1.287536102 | 0.197907495 | 0.60853894 |
| 0.06274918 | 1.287533763 | 0.197908309 | 0.60853894 |
| 0.269684386 | -1.287522863 | 0.197912106 | 0.60853894 |
| 0.168765881 | 1.287398453 | 0.197955443 | 0.608626165 |
| 2.465319628 | -1.287345656 | 0.197973837 | 0.608636692 |
| 1.955144029 | 1.287247779 | 0.198007939 | 0.608695507 |
| 0.778046478 | -1.286926462 | 0.198119921 | 0.608993706 |
| 0.431444808 | -1.286846076 | 0.198147944 | 0.609033799 |

| | | | |
|---|---|---|---|
| 0.402153405 | -1.286684105 | 0.198204415 | 0.609108436 |
| 1.114350865 | -1.286649469 | 0.198216493 | 0.609108436 |
| 1.171621527 | 1.286608252 | 0.198230866 | 0.609108436 |
| 0.419716536 | -1.286604565 | 0.198232152 | 0.609108436 |
| 1.14431426 | -1.286555743 | 0.198249178 | 0.609114719 |
| 0.148177105 | 1.286429731 | 0.198293128 | 0.609118397 |
| 0.175186516 | 1.286415087 | 0.198298236 | 0.609118397 |
| 0.32862499 | -1.286385521 | 0.198308549 | 0.609118397 |
| 2.421867261 | 1.286380498 | 0.198310301 | 0.609118397 |
| 0.108503606 | -1.286243833 | 0.198357978 | 0.609218814 |
| 0.223056979 | 1.286103915 | 0.198406798 | 0.609322728 |
| 0.246282993 | 1.285958427 | 0.198457571 | 0.609411982 |
| 0.318203969 | 1.28593474 | 0.198465838 | 0.609411982 |
| 0.292048192 | 1.285830382 | 0.198502265 | 0.609442897 |
| 0.249541024 | -1.285820009 | 0.198505885 | 0.609442897 |
| 1.481851456 | -1.28548459 | 0.198622998 | 0.609756408 |
| 0.146820355 | -1.285310848 | 0.198683681 | 0.609864822 |
| 0.200519729 | -1.285293204 | 0.198689844 | 0.609864822 |
| 0.143734629 | 1.285254647 | 0.198703313 | 0.609864822 |
| 0.223039028 | 1.285064307 | 0.198769813 | 0.610022876 |
| 1.007162956 | -1.285007838 | 0.198789545 | 0.61002766 |
| 0.180377582 | -1.284973972 | 0.19880138 | 0.61002766 |
| 0.070615968 | 1.284808316 | 0.198859276 | 0.610073866 |
| 0.448891549 | -1.284797003 | 0.19886323 | 0.610073866 |
| 0.142947272 | 1.284771786 | 0.198872045 | 0.610073866 |
| 0.537246064 | -1.28475916 | 0.198876458 | 0.610073866 |
| 0.176509767 | 1.284699386 | 0.198897353 | 0.610091933 |
| 0.384711879 | 1.284539111 | 0.198953388 | 0.610172978 |
| 0.091040959 | -1.284537963 | 0.198953789 | 0.610172978 |
| 0.578282856 | -1.284477703 | 0.19897486 | 0.610191573 |
| 1.078734795 | -1.284346694 | 0.199020676 | 0.610268942 |
| 1.440753531 | 1.284319722 | 0.199030109 | 0.610268942 |
| 0.32296445 | 1.284230775 | 0.19906122 | 0.610318308 |
| 0.298128821 | -1.283949511 | 0.199159622 | 0.610573964 |
| 1.9144095 | 1.283834225 | 0.199199966 | 0.610651602 |
| 0.398078006 | -1.283558457 | 0.199296493 | 0.61077853 |
| 0.353444257 | 1.283548115 | 0.199300114 | 0.61077853 |
| 0.157666375 | 1.283538673 | 0.19930342 | 0.61077853 |
| 1.55633336 | 1.283520588 | 0.199309751 | 0.61077853 |
| 0.973699931 | -1.283501363 | 0.199316482 | 0.61077853 |
| 0.83313416 | -1.283360689 | 0.19936574 | 0.610883431 |
| 0.22256753 | 1.283310393 | 0.199383353 | 0.610891362 |
| 0.605943745 | -1.283223026 | 0.199413951 | 0.610939072 |
| 0.087185351 | -1.283141052 | 0.199442664 | 0.610980999 |
| 0.895308437 | -1.283078211 | 0.199464677 | 0.611002397 |

| | | | |
|---|---|---|---|
| 0.379587667 | -1.282856454 | 0.199542371 | 0.611173436 |
| 0.25382123 | -1.282833037 | 0.199550577 | 0.611173436 |
| 0.538842681 | 1.282694716 | 0.199599052 | 0.611224979 |
| 2.011299087 | 1.282645352 | 0.199616354 | 0.611224979 |
| 0.10660574 | 1.282635788 | 0.199619706 | 0.611224979 |
| 0.172045299 | -1.28261344 | 0.199627539 | 0.611224979 |
| 0.636197316 | -1.282568653 | 0.199643238 | 0.611227017 |
| 0.202343407 | -1.282430927 | 0.199691521 | 0.611328805 |
| 2.418242797 | 1.28200632 | 0.199840429 | 0.611699097 |
| 0.264544198 | -1.282000225 | 0.199842567 | 0.611699097 |
| 0.592815739 | 1.281772296 | 0.199922535 | 0.611897804 |
| 2.459820797 | -1.281721305 | 0.199940429 | 0.611902184 |
| 0.831226574 | -1.281644048 | 0.199967541 | 0.611902184 |
| 1.999543123 | 1.281591021 | 0.199986152 | 0.611902184 |
| 0.167560907 | -1.281587745 | 0.199987301 | 0.611902184 |
| 1.468873382 | 1.281553799 | 0.199999216 | 0.611902184 |
| 0.210736564 | -1.281364754 | 0.200065578 | 0.611995723 |
| 0.240603059 | -1.281354784 | 0.200069078 | 0.611995723 |
| 0.376435992 | -1.281299751 | 0.2000884 | 0.611995723 |
| 0.158427856 | 1.281264975 | 0.200100611 | 0.611995723 |
| 0.215973834 | 1.281249194 | 0.200106152 | 0.611995723 |
| 0.719565513 | 1.281209464 | 0.200120103 | 0.611995723 |
| 0.401228723 | -1.281115608 | 0.200153063 | 0.612019798 |
| 1.063934126 | -1.281101318 | 0.200158081 | 0.612019798 |
| 0.874775076 | 1.280939558 | 0.200214897 | 0.612120837 |
| 0.454462264 | -1.280921512 | 0.200221236 | 0.612120837 |
| 0.207337066 | 1.280655242 | 0.200314787 | 0.612339286 |
| 0.162688205 | 1.280567178 | 0.200345735 | 0.612339286 |
| 0.262484206 | -1.280535323 | 0.20035693 | 0.612339286 |
| 0.112141484 | 1.280492283 | 0.200372057 | 0.612339286 |
| 0.138363259 | 1.280475942 | 0.200377801 | 0.612339286 |
| 0.21344608 | -1.280460996 | 0.200383054 | 0.612339286 |
| 0.164966819 | 1.280280807 | 0.200446395 | 0.612435457 |
| 2.449308556 | -1.280266193 | 0.200451533 | 0.612435457 |
| 0.119031265 | -1.280242924 | 0.200459714 | 0.612435457 |
| 0.354011408 | -1.280178901 | 0.200482225 | 0.612447243 |
| 0.451097663 | 1.280146268 | 0.200493699 | 0.612447243 |
| 0.097920313 | -1.279749266 | 0.200633332 | 0.612779308 |
| 0.12830269 | 1.279730304 | 0.200640003 | 0.612779308 |
| 0.205626992 | -1.279708654 | 0.20064762 | 0.612779308 |
| 1.521928275 | 1.279556923 | 0.200701008 | 0.612896319 |
| 1.090634416 | -1.279391895 | 0.200759087 | 0.613027634 |
| 0.624122173 | -1.279285442 | 0.200796557 | 0.613096007 |
| 0.15708795 | 1.27913162 | 0.20085071 | 0.613215302 |
| 0.364035553 | -1.278936713 | 0.200919343 | 0.613375495 |

| | | | |
|---|---|---|---|
| 0.788448341 | -1.278896936 | 0.200933352 | 0.613375495 |
| 0.100046006 | 1.278489352 | 0.201076937 | 0.613743456 |
| 0.491036603 | -1.278451551 | 0.201090257 | 0.613743456 |
| 1.06527044 | -1.27842624 | 0.201099177 | 0.613743456 |
| 0.541978188 | 1.278235679 | 0.20116634 | 0.613902352 |
| 0.344031532 | -1.277910828 | 0.20128087 | 0.614171977 |
| 0.712709699 | 1.27789939 | 0.201284903 | 0.614171977 |
| 1.009054298 | -1.277801678 | 0.201319363 | 0.614231025 |
| 0.468339214 | 1.277707103 | 0.20135272 | 0.614286702 |
| 0.110631832 | -1.277643138 | 0.201375283 | 0.614309443 |
| 0.633243791 | 1.277587417 | 0.20139494 | 0.614322604 |
| 0.281143416 | -1.277545064 | 0.201409881 | 0.614322604 |
| 0.188930687 | 1.277502422 | 0.201424926 | 0.614322604 |
| 0.279803494 | 1.277397355 | 0.201461998 | 0.614361081 |
| 1.033740895 | -1.277381019 | 0.201467763 | 0.614361081 |
| 0.394134453 | -1.277294868 | 0.201498165 | 0.614363401 |
| 0.087305103 | 1.277293226 | 0.201498744 | 0.614363401 |
| 1.165326373 | -1.277217359 | 0.20152552 | 0.614398965 |
| 0.239328683 | 1.277008301 | 0.201599317 | 0.614577867 |
| 0.310009771 | 1.276614689 | 0.201738314 | 0.614923521 |
| 0.468727971 | -1.276589896 | 0.201747071 | 0.614923521 |
| 0.141359609 | 1.276558747 | 0.201758074 | 0.614923521 |
| 2.52797152 | 1.276448187 | 0.201797131 | 0.614996459 |
| 0.664517419 | -1.276400021 | 0.201814149 | 0.615002224 |
| 0.615230155 | -1.276184188 | 0.201890417 | 0.615124728 |
| 0.208193828 | -1.276180734 | 0.201891637 | 0.615124728 |
| 0.13565393 | 1.276157818 | 0.201899737 | 0.615124728 |
| 0.171018973 | -1.275796604 | 0.202027428 | 0.615467644 |
| 0.164085332 | -1.275713337 | 0.202056872 | 0.615492572 |
| 0.839467359 | -1.275673607 | 0.202070922 | 0.615492572 |
| 0.794469729 | 1.275610185 | 0.202093352 | 0.615492572 |
| 0.130070461 | 1.275602234 | 0.202096164 | 0.615492572 |
| 0.209068982 | -1.27552186 | 0.202124592 | 0.615517412 |
| 0.395357908 | -1.27547736 | 0.202140333 | 0.615517412 |
| 0.10189108 | 1.275439449 | 0.202153743 | 0.615517412 |
| 0.38028165 | -1.275396792 | 0.202168834 | 0.615517412 |
| 0.123490677 | 1.275365187 | 0.202180015 | 0.615517412 |
| 0.143806569 | 1.275218773 | 0.202231819 | 0.615598167 |
| 0.207419786 | -1.275200388 | 0.202238324 | 0.615598167 |
| 0.285769491 | -1.275161846 | 0.202251963 | 0.615598167 |
| 1.024959574 | 1.274966117 | 0.202321235 | 0.615762915 |
| 0.245017905 | 1.27489739 | 0.202345563 | 0.615790861 |
| 0.289612991 | -1.274783489 | 0.202385886 | 0.615867477 |
| 0.155829025 | 1.274516249 | 0.202480518 | 0.616109332 |
| 0.086802862 | 1.274411363 | 0.202517667 | 0.616131013 |

| | | | |
|---|---|---|---|
| 0.518330105 | 1.274410562 | 0.202517951 | 0.616131013 |
| 0.287434414 | -1.274173692 | 0.202601866 | 0.616340193 |
| 0.215009079 | 1.274040615 | 0.202649023 | 0.616437525 |
| 1.571993884 | 1.273956103 | 0.202678974 | 0.61648251 |
| 0.166790607 | 1.273883432 | 0.202704731 | 0.616514733 |
| 0.281607333 | -1.273817033 | 0.202728267 | 0.616540197 |
| 0.230134875 | -1.27375527 | 0.202750162 | 0.616560342 |
| 0.638222804 | 1.273674835 | 0.202778679 | 0.616560342 |
| 0.103421192 | 1.273670022 | 0.202780385 | 0.616560342 |
| 0.118156147 | 1.273608185 | 0.20280231 | 0.616580895 |
| 0.251469979 | -1.273497181 | 0.202841672 | 0.616613277 |
| 0.918333578 | -1.273492613 | 0.202843292 | 0.616613277 |
| 0.622313133 | 1.27335881 | 0.202890747 | 0.616711422 |
| 1.283078728 | -1.27282414 | 0.203080453 | 0.617112847 |
| 0.19618748 | 1.272784748 | 0.203094435 | 0.617112847 |
| 0.243136075 | 1.27276481 | 0.203101512 | 0.617112847 |
| 1.046484121 | 1.272750165 | 0.20310671 | 0.617112847 |
| 0.456555699 | -1.272748701 | 0.20310723 | 0.617112847 |
| 0.409978105 | -1.272729968 | 0.20311388 | 0.617112847 |
| 2.449935593 | -1.272559743 | 0.203174312 | 0.617198392 |
| 0.075493043 | 1.272530909 | 0.203184549 | 0.617198392 |
| 0.499454412 | 1.272522383 | 0.203187576 | 0.617198392 |
| 0.087902799 | 1.272451291 | 0.20321282 | 0.617228959 |
| 0.14252796 | -1.272341755 | 0.203251719 | 0.617300993 |
| 1.533863059 | 1.272239306 | 0.203288106 | 0.617365388 |
| 0.176627376 | 1.271992983 | 0.203375613 | 0.617501941 |
| 0.642393515 | -1.271992152 | 0.203375908 | 0.617501941 |
| 0.254902278 | -1.271914248 | 0.203403589 | 0.617501941 |
| 0.309350522 | 1.271827247 | 0.203434506 | 0.617501941 |
| 1.515514706 | 1.271825704 | 0.203435054 | 0.617501941 |
| 0.447538966 | 1.271786546 | 0.20344897 | 0.617501941 |
| 0.740349624 | -1.271776405 | 0.203452575 | 0.617501941 |
| 1.027402961 | -1.271742181 | 0.203464738 | 0.617501941 |
| 0.440199931 | -1.271728052 | 0.20346976 | 0.617501941 |
| 0.366764741 | -1.271667877 | 0.203491149 | 0.617520758 |
| 0.365840403 | -1.271521309 | 0.203543252 | 0.617632773 |
| 1.115061435 | -1.271411664 | 0.203582235 | 0.617704964 |
| 0.450137805 | 1.271328022 | 0.203611978 | 0.617749107 |
| 0.14744483 | -1.271130798 | 0.203682121 | 0.617915808 |
| 0.273857652 | 1.270923257 | 0.203755952 | 0.61805591 |
| 0.262401189 | 1.270915519 | 0.203758705 | 0.61805591 |
| 0.119256337 | -1.270802317 | 0.203798984 | 0.618131973 |
| 1.960769123 | -1.270536445 | 0.20389361 | 0.618308716 |
| 0.353299269 | -1.270534045 | 0.203894464 | 0.618308716 |
| 2.479614499 | -1.270510404 | 0.203902879 | 0.618308716 |

| | | | |
| --- | --- | --- | --- |
| 0.245423632 | -1.270454442 | 0.203922801 | 0.61832301 |
| 0.505222021 | -1.270388478 | 0.203946285 | 0.618343154 |
| 0.274184638 | -1.270323915 | 0.203969273 | 0.618343154 |
| 0.273557501 | 1.270221817 | 0.204005628 | 0.618343154 |
| 0.163567671 | -1.270177175 | 0.204021526 | 0.618343154 |
| 0.722767799 | 1.2701473 | 0.204032166 | 0.618343154 |
| 0.147797436 | -1.270027374 | 0.20407488 | 0.618343154 |
| 0.171832428 | -1.270015744 | 0.204079022 | 0.618343154 |
| 0.056179216 | 1.269991322 | 0.204087721 | 0.618343154 |
| 0.319283034 | 1.269953653 | 0.20410114 | 0.618343154 |
| 0.177765196 | -1.269913183 | 0.204115557 | 0.618343154 |
| 0.585289493 | -1.269912066 | 0.204115954 | 0.618343154 |
| 0.265026313 | 1.269829958 | 0.204145207 | 0.618343154 |
| 1.057836748 | -1.269817893 | 0.204149506 | 0.618343154 |
| 0.147665528 | 1.269757903 | 0.20417088 | 0.618343154 |
| 0.484913817 | 1.26973865 | 0.204177741 | 0.618343154 |
| 0.202732021 | 1.269717239 | 0.20418537 | 0.618343154 |
| 0.258792541 | 1.269709893 | 0.204187987 | 0.618343154 |
| 0.179049282 | 1.269596028 | 0.204228565 | 0.618395231 |
| 0.5210517 | 1.269576279 | 0.204235603 | 0.618395231 |
| 1.151376414 | -1.26931751 | 0.204327844 | 0.618628451 |
| 0.1529391 | 1.269155826 | 0.204385493 | 0.618729727 |
| 0.158208284 | -1.269138334 | 0.20439173 | 0.618729727 |
| 0.356136204 | 1.269080818 | 0.204412241 | 0.618745749 |
| 0.588593643 | -1.268969271 | 0.204452024 | 0.618803107 |
| 0.220754395 | -1.268942341 | 0.20446163 | 0.618803107 |
| 0.5062027 | 1.268735587 | 0.204535385 | 0.618968124 |
| 0.28036041 | -1.268660162 | 0.204562297 | 0.618968124 |
| 0.568883779 | -1.26858829 | 0.204587943 | 0.618968124 |
| 0.233310617 | -1.268580993 | 0.204590547 | 0.618968124 |
| 2.513161389 | -1.268576157 | 0.204592273 | 0.618968124 |
| 0.425050953 | -1.268316193 | 0.204685057 | 0.619202755 |
| 0.245905422 | -1.2682614 | 0.204704617 | 0.619215855 |
| 0.173353131 | -1.268119374 | 0.204755324 | 0.619323162 |
| 0.616488067 | -1.26802757 | 0.204788105 | 0.619376238 |
| 1.965995725 | -1.267967199 | 0.204809664 | 0.619395369 |
| 0.347161899 | -1.267801417 | 0.204868876 | 0.619528357 |
| 0.276026462 | -1.267678682 | 0.204912721 | 0.619614859 |
| 0.283112328 | 1.267546487 | 0.204959953 | 0.61971159 |
| 1.952665453 | -1.267344384 | 0.205032177 | 0.619883867 |
| 0.097369271 | -1.267248905 | 0.205066304 | 0.619940947 |
| 0.240658593 | 1.267079834 | 0.205126745 | 0.620075205 |
| 0.695922653 | 1.26703936 | 0.205141217 | 0.620075205 |
| 0.3128534 | 1.266835003 | 0.205214293 | 0.62024998 |
| 0.715276226 | 1.266515859 | 0.205328455 | 0.620527128 |

| | | | |
|---|---|---|---|
| 0.44059755 | -1.266481844 | 0.205340626 | 0.620527128 |
| 1.440810769 | -1.266450681 | 0.205351776 | 0.620527128 |
| 0.426638264 | -1.266395983 | 0.205371348 | 0.620540151 |
| 1.885269552 | 1.266130226 | 0.205466463 | 0.620767895 |
| 0.311777218 | 1.266097716 | 0.2054781 | 0.620767895 |
| 0.151517999 | 1.266057421 | 0.205492525 | 0.620767895 |
| 0.41702097 | 1.265899062 | 0.205549222 | 0.620893037 |
| 0.424730095 | -1.265844825 | 0.205568643 | 0.620905571 |
| 0.144338146 | -1.265734457 | 0.205608168 | 0.620954047 |
| 0.158206615 | -1.265714716 | 0.205615238 | 0.620954047 |
| 1.119663276 | 1.265503768 | 0.205690799 | 0.621136103 |
| 0.136301225 | -1.265287605 | 0.205768248 | 0.621303743 |
| 1.183924318 | 1.265213659 | 0.205794748 | 0.621303743 |
| 0.644030928 | -1.265176659 | 0.205808008 | 0.621303743 |
| 0.143183072 | -1.265173156 | 0.205809263 | 0.621303743 |
| 0.486927368 | 1.265133181 | 0.20582359 | 0.621303743 |
| 0.940203774 | -1.265092977 | 0.205838 | 0.621303743 |
| 0.374498373 | 1.26495928 | 0.205885925 | 0.621386894 |
| 0.971723437 | -1.264930857 | 0.205896115 | 0.621386894 |
| 0.323341833 | 1.264633006 | 0.206002916 | 0.62166307 |
| 1.086814028 | -1.264458975 | 0.206065337 | 0.621805289 |
| 0.178642213 | 1.264252715 | 0.206139336 | 0.62198242 |
| 0.064480419 | 1.264142085 | 0.206179034 | 0.622012783 |
| 1.112850583 | -1.264107869 | 0.206191313 | 0.622012783 |
| 0.296516626 | 1.264096773 | 0.206195295 | 0.622012783 |
| 0.469075537 | 1.263929428 | 0.206255358 | 0.622147741 |
| 0.27625972 | -1.263886866 | 0.206270637 | 0.622147741 |
| 0.376301732 | -1.26359249 | 0.20637633 | 0.622406025 |
| 0.036318032 | 1.263563096 | 0.206386887 | 0.622406025 |
| 0.370993219 | -1.263352736 | 0.206462442 | 0.6225877 |
| 1.996345975 | -1.263232551 | 0.206505618 | 0.622594294 |
| 1.582727287 | -1.263184361 | 0.206522932 | 0.622594294 |
| 0.154162557 | 1.263155816 | 0.206533188 | 0.622594294 |
| 0.364419311 | 1.26314922 | 0.206535558 | 0.622594294 |
| 0.229482089 | 1.263117832 | 0.206546837 | 0.622594294 |
| 0.23907847 | -1.263090921 | 0.206556506 | 0.622594294 |
| 0.342771996 | -1.263026214 | 0.206579759 | 0.622618224 |
| 1.949408952 | -1.262824373 | 0.206652304 | 0.622777064 |
| 1.950562681 | -1.262752965 | 0.206677973 | 0.622777064 |
| 0.958952233 | 1.26275174 | 0.206678413 | 0.622777064 |
| 0.078363555 | -1.262478033 | 0.206776826 | 0.622910163 |
| 0.446903079 | 1.262453577 | 0.206785621 | 0.622910163 |
| 0.446903079 | 1.262453577 | 0.206785621 | 0.622910163 |
| 0.665842297 | -1.262438958 | 0.206790878 | 0.622910163 |
| 0.708135498 | 1.262415852 | 0.206799188 | 0.622910163 |

| | | | |
|---|---|---|---|
| 0.140888831 | -1.262338448 | 0.206827028 | 0.622918099 |
| 2.002111598 | 1.262256499 | 0.206856504 | 0.622918099 |
| 0.741889373 | -1.262203126 | 0.206875704 | 0.622918099 |
| 0.741889373 | -1.262203126 | 0.206875704 | 0.622918099 |
| 0.294473017 | -1.262181889 | 0.206883344 | 0.622918099 |
| 0.176345702 | 1.26215297 | 0.206893748 | 0.622918099 |
| 0.207009842 | -1.261977726 | 0.206956801 | 0.623061802 |
| 0.113696566 | -1.261915775 | 0.206979095 | 0.623073239 |
| 0.421527409 | 1.261860603 | 0.20699895 | 0.623073239 |
| 0.627496391 | 1.261839419 | 0.207006575 | 0.623073239 |
| 0.345268539 | -1.261752272 | 0.207037941 | 0.62312152 |
| 0.089495492 | -1.261638579 | 0.207078868 | 0.623183031 |
| 0.405454469 | 1.26161034 | 0.207089034 | 0.623183031 |
| 0.983602023 | -1.261485469 | 0.207133992 | 0.623272191 |
| 0.446466219 | -1.261403801 | 0.207163399 | 0.623314548 |
| 0.574349116 | -1.261318915 | 0.207193969 | 0.623359927 |
| 0.130044619 | -1.261276777 | 0.207209145 | 0.623359927 |
| 0.136274936 | 1.261118918 | 0.207266006 | 0.623461573 |
| 0.366497966 | -1.261097832 | 0.207273601 | 0.623461573 |
| 1.127779383 | 1.261032497 | 0.207297139 | 0.623486247 |
| 0.306116647 | -1.260895437 | 0.207346522 | 0.623588646 |
| 0.790905209 | -1.260779169 | 0.207388421 | 0.623668522 |
| 1.466165471 | 1.260576096 | 0.207461616 | 0.623842494 |
| 0.401107845 | 1.260431547 | 0.207513727 | 0.623915074 |
| 0.161241497 | 1.260408543 | 0.207522022 | 0.623915074 |
| 0.420662433 | 1.260381454 | 0.207531789 | 0.623915074 |
| 1.153357863 | -1.260309244 | 0.207557827 | 0.623947218 |
| 0.068219172 | -1.260125266 | 0.207624177 | 0.624100532 |
| 0.486819476 | 1.260057784 | 0.207648518 | 0.624127555 |
| 0.872424697 | -1.259832478 | 0.207729801 | 0.624325713 |
| 0.278622011 | -1.259653152 | 0.207794512 | 0.62447404 |
| 1.157232483 | -1.25955765 | 0.207828981 | 0.624531465 |
| 1.179252046 | 1.259261605 | 0.207935856 | 0.624746649 |
| 0.632198286 | -1.259261425 | 0.207935922 | 0.624746649 |
| 0.289482399 | -1.259231611 | 0.207946687 | 0.624746649 |
| 0.302480772 | 1.259058404 | 0.208009237 | 0.624863582 |
| 0.40740587 | -1.259038723 | 0.208016346 | 0.624863582 |
| 0.16039368 | -1.258912373 | 0.208061984 | 0.624954503 |
| 0.303837305 | -1.258847465 | 0.208085433 | 0.624978763 |
| 1.045639177 | -1.258749448 | 0.208120845 | 0.62503895 |
| 0.296636188 | -1.258489659 | 0.208214725 | 0.62523005 |
| 0.324605595 | -1.258488257 | 0.208215231 | 0.62523005 |
| 0.329081297 | 1.258403974 | 0.208245696 | 0.625275348 |
| 0.259163939 | -1.258360829 | 0.208261292 | 0.625276 |
| 0.7370143 | -1.258176506 | 0.20832793 | 0.625429887 |

| | | | |
|---|---|---|---|
| 0.048138659 | 1.257910713 | 0.208424049 | 0.625585488 |
| 0.432544259 | 1.257868613 | 0.208439277 | 0.625585488 |
| 0.735591507 | -1.257833593 | 0.208451944 | 0.625585488 |
| 0.196547367 | -1.257829531 | 0.208453413 | 0.625585488 |
| 1.585377772 | -1.25778553 | 0.20846933 | 0.625585488 |
| 0.159287121 | 1.257777932 | 0.208472079 | 0.625585488 |
| 0.213868365 | -1.257644474 | 0.208520362 | 0.625684196 |
| 0.094107443 | -1.25744933 | 0.208590976 | 0.625849894 |
| 0.092348963 | -1.257389518 | 0.208612623 | 0.625868656 |
| 1.063124061 | -1.257326295 | 0.208635506 | 0.625891124 |
| 0.127675944 | 1.257159298 | 0.208695959 | 0.625984904 |
| 0.528583293 | 1.257121484 | 0.208709649 | 0.625984904 |
| 0.267583103 | -1.25711235 | 0.208712956 | 0.625984904 |
| 0.133903118 | 1.25702252 | 0.208745481 | 0.626003704 |
| 2.475856403 | -1.256951847 | 0.208771073 | 0.626003704 |
| 0.408763961 | -1.256940019 | 0.208775356 | 0.626003704 |
| 0.066720383 | -1.256924954 | 0.208780811 | 0.626003704 |
| 1.395321274 | 1.25686603 | 0.208802151 | 0.626021522 |
| 1.080758756 | 1.256821824 | 0.208818162 | 0.62602336 |
| 0.198787169 | -1.256773208 | 0.20883577 | 0.62602999 |
| 0.410982611 | -1.256625638 | 0.208889226 | 0.62614407 |
| 0.749144184 | -1.256544819 | 0.208918507 | 0.626185673 |
| 0.311196 | -1.255964517 | 0.209128835 | 0.626732438 |
| 0.284424208 | 1.255922951 | 0.209143906 | 0.626732438 |
| 1.620724154 | -1.255913945 | 0.209147172 | 0.626732438 |
| 0.255202324 | -1.255704159 | 0.209223251 | 0.62690052 |
| 0.572020206 | -1.255652751 | 0.209241897 | 0.62690052 |
| 3.111132122 | -1.255628227 | 0.209250792 | 0.62690052 |
| 0.170103678 | -1.25558923 | 0.209264938 | 0.62690052 |
| 0.577527958 | 1.25541628 | 0.209327683 | 0.627042284 |
| 1.563859421 | -1.255320938 | 0.209362277 | 0.62709971 |
| 0.127923477 | 1.255230635 | 0.209395048 | 0.627151664 |
| 0.694163833 | 1.255111628 | 0.20943824 | 0.627182413 |
| 0.738493564 | -1.255097968 | 0.209443198 | 0.627182413 |
| 1.087090513 | 1.255074844 | 0.209451591 | 0.627182413 |
| 0.275743163 | 1.254878548 | 0.209522852 | 0.627260478 |
| 1.355007903 | -1.25485905 | 0.209529932 | 0.627260478 |
| 1.224897576 | -1.254845507 | 0.209534849 | 0.627260478 |
| 0.211596902 | -1.254795432 | 0.209553031 | 0.627260478 |
| 0.067406571 | 1.25479056 | 0.2095548 | 0.627260478 |
| 0.196616976 | -1.254713887 | 0.209582643 | 0.627278941 |
| 0.086685701 | 1.254688603 | 0.209591825 | 0.627278941 |
| 0.086428231 | 1.254594922 | 0.209625848 | 0.627332948 |
| 0.21948415 | 1.254512931 | 0.209655628 | 0.627332948 |
| 1.990634631 | -1.254511217 | 0.209656251 | 0.627332948 |

| | | | |
| --- | --- | --- | --- |
| 0.40278013 | 1.254468995 | 0.209671588 | 0.627332948 |
| 0.333966016 | -1.254292831 | 0.209735589 | 0.627478261 |
| 0.062981269 | -1.254172928 | 0.209779158 | 0.627562431 |
| 0.185665104 | -1.254063287 | 0.209819003 | 0.62762272 |
| 0.427147932 | 1.254032524 | 0.209830184 | 0.62762272 |
| 1.118618948 | -1.253593696 | 0.209989724 | 0.628053714 |
| 0.147670461 | 1.25349386 | 0.210026032 | 0.628116103 |
| 0.787040994 | -1.253366034 | 0.210072527 | 0.62818222 |
| 0.247839291 | 1.253322996 | 0.210088183 | 0.62818222 |
| 1.020497527 | -1.253285327 | 0.210101886 | 0.62818222 |
| 0.099805573 | 1.253263185 | 0.210109942 | 0.62818222 |
| 0.181652848 | -1.253204362 | 0.210131343 | 0.62820001 |
| 1.042942719 | 1.253018895 | 0.21019883 | 0.628349962 |
| 0.384970649 | -1.25298158 | 0.21021241 | 0.628349962 |
| 0.141130196 | -1.252889696 | 0.210245852 | 0.628403724 |
| 0.253381231 | 1.252811576 | 0.210274288 | 0.628424323 |
| 1.082329466 | -1.252785838 | 0.210283657 | 0.628424323 |
| 2.573624478 | -1.252584985 | 0.210356782 | 0.628596652 |
| 1.019262766 | -1.252533101 | 0.210375675 | 0.628606907 |
| 1.488987031 | -1.25218473 | 0.210502559 | 0.628939818 |
| 0.614436994 | -1.251908032 | 0.210603378 | 0.629194807 |
| 0.943732888 | 1.251826145 | 0.210633221 | 0.62923773 |
| 0.520098871 | 1.251400884 | 0.210788255 | 0.629503662 |
| 0.520098871 | 1.251400884 | 0.210788255 | 0.629503662 |
| 0.520098871 | 1.251400884 | 0.210788255 | 0.629503662 |
| 0.167650517 | 1.251361053 | 0.21080278 | 0.629503662 |
| 0.581382706 | 1.251315046 | 0.210819558 | 0.629503662 |
| 0.340372473 | 1.25128976 | 0.21082878 | 0.629503662 |
| 0.622238752 | -1.251284714 | 0.21083062 | 0.629503662 |
| 0.205263355 | 1.251185443 | 0.210866828 | 0.629565538 |
| 0.642486217 | -1.251043652 | 0.210918552 | 0.629673726 |
| 0.405646409 | -1.250970091 | 0.21094539 | 0.629705876 |
| 0.448350819 | -1.250929235 | 0.210960296 | 0.629705876 |
| 0.117054136 | 1.250847727 | 0.210990038 | 0.62974842 |
| 0.169323177 | 1.250568277 | 0.211092031 | 0.629953122 |
| 0.486459001 | -1.250494158 | 0.211119088 | 0.629953122 |
| 0.721639337 | 1.250487703 | 0.211121445 | 0.629953122 |
| 0.58073035 | -1.250468041 | 0.211128623 | 0.629953122 |
| 0.717373653 | -1.250434566 | 0.211140844 | 0.629953122 |
| 0.889976843 | 1.250405147 | 0.211151585 | 0.629953122 |
| 0.114919343 | 1.250319012 | 0.211183036 | 0.630000725 |
| 0.660948634 | -1.250192962 | 0.211229067 | 0.630055324 |
| 0.598762938 | -1.250184025 | 0.211232331 | 0.630055324 |
| 0.386243724 | -1.250078391 | 0.211270913 | 0.63005838 |
| 0.364819227 | -1.250044743 | 0.211283203 | 0.63005838 |

| | | | |
| --- | --- | --- | --- |
| 1.07961657 | 1.250030118 | 0.211288546 | 0.63005838 |
| 0.99822877 | -1.250011512 | 0.211295342 | 0.63005838 |
| 0.413990261 | 1.249878377 | 0.21134398 | 0.630145382 |
| 0.302453782 | -1.249846801 | 0.211355516 | 0.630145382 |
| 0.295593986 | -1.249641176 | 0.211430655 | 0.630315959 |
| 0.346996929 | -1.249605386 | 0.211443735 | 0.630315959 |
| 0.323303989 | 1.249500255 | 0.21148216 | 0.630368735 |
| 0.627170114 | 1.249461032 | 0.211496498 | 0.630368735 |
| 0.99597064 | -1.249379918 | 0.21152615 | 0.630368735 |
| 0.155890416 | -1.24935371 | 0.211535731 | 0.630368735 |
| 0.0975748 | 1.249327544 | 0.211545297 | 0.630368735 |
| 0.594502199 | 1.249302473 | 0.211554464 | 0.630368735 |
| 0.488648182 | -1.249089486 | 0.211632346 | 0.630554588 |
| 1.086771299 | -1.249007708 | 0.211662255 | 0.630565989 |
| 0.061104264 | -1.248994214 | 0.21166719 | 0.630565989 |
| 0.080183728 | 1.248816958 | 0.21173203 | 0.630712937 |
| 0.364961337 | -1.248649122 | 0.211793437 | 0.630849639 |
| 0.180526231 | 1.248514489 | 0.211842706 | 0.630950167 |
| 0.486476311 | -1.248323635 | 0.211912562 | 0.631081688 |
| 0.582053631 | 1.248309033 | 0.211917907 | 0.631081688 |
| 1.974198665 | 1.248194602 | 0.2119598 | 0.631104134 |
| 0.369094327 | -1.248159569 | 0.211972627 | 0.631104134 |
| 0.355327666 | 1.24814356 | 0.211978489 | 0.631104134 |
| 0.573610035 | 1.248118855 | 0.211987534 | 0.631104134 |
| 1.316359125 | -1.247745097 | 0.212124421 | 0.631464191 |
| 0.714089576 | -1.247703828 | 0.212139539 | 0.631464191 |
| 0.26651077 | -1.247655881 | 0.212157105 | 0.631470246 |
| 0.223367173 | 1.247488619 | 0.212218391 | 0.631510783 |
| 0.439707433 | -1.247473079 | 0.212224085 | 0.631510783 |
| 1.054496103 | -1.247431543 | 0.212239307 | 0.631510783 |
| 0.189426934 | -1.247413723 | 0.212245837 | 0.631510783 |
| 0.317071132 | -1.247406771 | 0.212248385 | 0.631510783 |
| 0.938113056 | -1.24730488 | 0.212285729 | 0.631520999 |
| 0.173450907 | -1.247256369 | 0.21230351 | 0.631520999 |
| 0.381853649 | -1.247241358 | 0.212309012 | 0.631520999 |
| 0.267173793 | 1.247227891 | 0.212313949 | 0.631520999 |
| 0.421490355 | 1.247160595 | 0.212338618 | 0.631548174 |
| 0.269040838 | 1.247085164 | 0.212366272 | 0.631557506 |
| 0.218314998 | 1.247064576 | 0.21237382 | 0.631557506 |
| 2.449880088 | 1.247024931 | 0.212388356 | 0.631557506 |
| 0.570051869 | 1.246645171 | 0.212527631 | 0.631865678 |
| 0.138474188 | 1.246618209 | 0.212537522 | 0.631865678 |
| 0.725341377 | 1.246615228 | 0.212538615 | 0.631865678 |
| 0.172369935 | 1.2465463 | 0.212563902 | 0.631894651 |
| 0.084798498 | 1.24636421 | 0.212630714 | 0.632047053 |

| | | | |
|---|---|---|---|
| 0.125689793 | -1.246285517 | 0.212659593 | 0.632086683 |
| 0.689579204 | -1.246141601 | 0.212712414 | 0.632196357 |
| 0.701076875 | -1.246052688 | 0.212745053 | 0.632196357 |
| 0.529251404 | 1.245994675 | 0.21276635 | 0.632196357 |
| 0.612699066 | -1.245986625 | 0.212769306 | 0.632196357 |
| 0.316113892 | 1.245949557 | 0.212782915 | 0.632196357 |
| 0.319559015 | 1.245920129 | 0.21279372 | 0.632196357 |
| 0.346115583 | -1.245880451 | 0.212808288 | 0.632196357 |
| 0.557087994 | -1.245846145 | 0.212820885 | 0.632196357 |
| 1.146408622 | 1.245687456 | 0.212879161 | 0.632280636 |
| 0.225081772 | -1.245684194 | 0.212880359 | 0.632280636 |
| 0.182389503 | 1.245513924 | 0.2129429 | 0.632420193 |
| 0.33917137 | -1.245225412 | 0.213048904 | 0.632661431 |
| 0.908117254 | -1.245166931 | 0.213070396 | 0.632661431 |
| 1.546635538 | 1.245165804 | 0.21307081 | 0.632661431 |
| 0.212694324 | 1.244958016 | 0.213147183 | 0.632841988 |
| 0.709387541 | -1.244796891 | 0.213206419 | 0.632971639 |
| 0.155664883 | -1.244730469 | 0.213230842 | 0.632997925 |
| 0.362599315 | -1.244251723 | 0.213406933 | 0.633474416 |
| 0.308404233 | -1.244153583 | 0.213443043 | 0.633535352 |
| 0.899370293 | -1.244046577 | 0.213482421 | 0.633603945 |
| 0.111972833 | -1.243960314 | 0.213514169 | 0.633603945 |
| 0.137452883 | 1.243916301 | 0.213530369 | 0.633603945 |
| 0.147261513 | -1.243903229 | 0.213535181 | 0.633603945 |
| 0.81188029 | -1.243875774 | 0.213545287 | 0.633603945 |
| 0.223242764 | 1.24383674 | 0.213559655 | 0.633603945 |
| 0.610478216 | -1.243765416 | 0.213585912 | 0.633635608 |
| 0.162603459 | -1.243704796 | 0.21360823 | 0.633655584 |
| 0.264563352 | 1.243513394 | 0.213678708 | 0.633818408 |
| 0.067734698 | -1.243364663 | 0.213733486 | 0.633934642 |
| 0.269772603 | 1.243200354 | 0.213794012 | 0.634067908 |
| 0.365104792 | 1.243117684 | 0.21382447 | 0.634111984 |
| 0.623218375 | 1.242968217 | 0.213879546 | 0.634229054 |
| 0.182924737 | -1.242879781 | 0.213912137 | 0.634267204 |
| 0.378720984 | -1.24283334 | 0.213929254 | 0.634267204 |
| 1.023491102 | 1.242806326 | 0.213939211 | 0.634267204 |
| 0.266311112 | -1.242711571 | 0.213974138 | 0.634294421 |
| 2.474662546 | -1.242654608 | 0.213995138 | 0.634294421 |
| 0.604148556 | -1.242654457 | 0.213995193 | 0.634294421 |
| 0.297231488 | -1.24255452 | 0.214032038 | 0.634349393 |
| 0.154900656 | 1.242519518 | 0.214044944 | 0.634349393 |
| 1.591721084 | -1.242223288 | 0.21415419 | 0.634575581 |
| 1.500589837 | -1.242200463 | 0.214162609 | 0.634575581 |
| 0.130033358 | -1.24218561 | 0.214168088 | 0.634575581 |
| 0.609356772 | 1.242045719 | 0.214219694 | 0.634635718 |

| | | | |
|---|---|---|---|
| 0.358955482 | -1.242021861 | 0.214228496 | 0.634635718 |
| 0.229653597 | 1.241991484 | 0.214239704 | 0.634635718 |
| 0.230872611 | -1.241961355 | 0.214250821 | 0.634635718 |
| 1.455437005 | -1.241473326 | 0.214430946 | 0.635122999 |
| 1.015777692 | -1.241360398 | 0.214472642 | 0.635181993 |
| 0.432711102 | -1.24133476 | 0.214482109 | 0.635181993 |
| 0.415148829 | 1.241102669 | 0.214567824 | 0.635335328 |
| 0.350550822 | 1.241056733 | 0.214584791 | 0.635335328 |
| 1.621968516 | 1.241038555 | 0.214591506 | 0.635335328 |
| 0.616761264 | -1.241021446 | 0.214597827 | 0.635335328 |
| 0.341126178 | 1.240942987 | 0.214626811 | 0.635335328 |
| 0.224226878 | -1.240933333 | 0.214630378 | 0.635335328 |
| 0.15904405 | 1.240898438 | 0.21464327 | 0.635335328 |
| 0.156849642 | -1.240817601 | 0.214673137 | 0.635373856 |
| 0.512241662 | 1.240756466 | 0.214695728 | 0.635373856 |
| 0.136391744 | 1.240736332 | 0.214703168 | 0.635373856 |
| 1.041368355 | -1.240538978 | 0.214776106 | 0.635532079 |
| 0.08965037 | -1.240465034 | 0.214803439 | 0.635532079 |
| 3.304922113 | -1.240464795 | 0.214803528 | 0.635532079 |
| 0.412874848 | -1.240338198 | 0.21485033 | 0.635607151 |
| 0.441471815 | -1.240310467 | 0.214860582 | 0.635607151 |
| 0.145671161 | 1.240269309 | 0.2148758 | 0.635607151 |
| 0.684111121 | 1.240220135 | 0.214893983 | 0.635614692 |
| 0.815412432 | 1.24008253 | 0.21494487 | 0.635700723 |
| 0.139901893 | -1.240056925 | 0.21495434 | 0.635700723 |
| 0.17774589 | -1.239932237 | 0.215000459 | 0.63579087 |
| 0.478319502 | 1.239854237 | 0.215029313 | 0.63582995 |
| 0.125106908 | -1.239320276 | 0.215226913 | 0.636350451 |
| 0.235311977 | -1.239262415 | 0.215248333 | 0.636350451 |
| 1.129234095 | -1.239251717 | 0.215252293 | 0.636350451 |
| 1.16027574 | -1.239170849 | 0.215282234 | 0.63639269 |
| 2.456939079 | 1.238908153 | 0.215379514 | 0.636551117 |
| 1.592524335 | 1.238841295 | 0.215404277 | 0.636551117 |
| 0.237238156 | 1.238837234 | 0.215405782 | 0.636551117 |
| 0.286977482 | 1.238828431 | 0.215409042 | 0.636551117 |
| 0.502629257 | -1.238788102 | 0.215423981 | 0.636551117 |
| 0.866110477 | 1.23877249 | 0.215429765 | 0.636551117 |
| 0.459024001 | 1.238646563 | 0.215476416 | 0.636642695 |
| 0.187582336 | 1.238348072 | 0.215587026 | 0.636923217 |
| 0.858946234 | -1.238286367 | 0.215609897 | 0.636944503 |
| 0.161380405 | 1.23811689 | 0.215672722 | 0.637083808 |
| 0.514350093 | -1.238046268 | 0.215698906 | 0.637114864 |
| 0.099390199 | -1.237948354 | 0.215735211 | 0.637175812 |
| 0.392578823 | 1.237649468 | 0.215846064 | 0.63738029 |
| 0.276799711 | 1.237593659 | 0.215866767 | 0.63738029 |

| | | | |
|---|---|---|---|
| 0.205281769 | -1.237590526 | 0.215867929 | 0.63738029 |
| 0.355240672 | 1.237588514 | 0.215868675 | 0.63738029 |
| 0.133100022 | 1.237550369 | 0.215882827 | 0.63738029 |
| 0.262643167 | -1.237190157 | 0.216016495 | 0.637728627 |
| 0.602056853 | -1.237123297 | 0.216041312 | 0.637755585 |
| 0.629181718 | 1.23693766 | 0.216110227 | 0.637912707 |
| 0.180441378 | -1.236808537 | 0.216158172 | 0.637986937 |
| 0.289111898 | 1.236785415 | 0.216166758 | 0.637986937 |
| 1.46866099 | 1.236535347 | 0.216259635 | 0.638136836 |
| 0.164252784 | 1.236463523 | 0.216286317 | 0.638136836 |
| 1.004605676 | 1.236432639 | 0.21629779 | 0.638136836 |
| 0.143118508 | 1.23642562 | 0.216300398 | 0.638136836 |
| 0.367912031 | 1.236335523 | 0.216333872 | 0.638136836 |
| 0.280035213 | -1.236327486 | 0.216336858 | 0.638136836 |
| 0.567911701 | 1.236308066 | 0.216344074 | 0.638136836 |
| 0.331036615 | 1.236294732 | 0.216349028 | 0.638136836 |
| 0.613358404 | 1.236268422 | 0.216358805 | 0.638136836 |
| 2.493064603 | -1.236099208 | 0.216421689 | 0.638232417 |
| 0.22691188 | -1.236079875 | 0.216428875 | 0.638232417 |
| 0.494003449 | -1.236016034 | 0.216452604 | 0.638232417 |
| 0.694093419 | 1.235919987 | 0.216488307 | 0.638232417 |
| 1.99059827 | -1.235917718 | 0.21648915 | 0.638232417 |
| 1.574245438 | -1.23585919 | 0.216510909 | 0.638232417 |
| 0.435169517 | 1.235826517 | 0.216523056 | 0.638232417 |
| 2.474260001 | 1.235796682 | 0.216534149 | 0.638232417 |
| 0.899695957 | -1.23577322 | 0.216542872 | 0.638232417 |
| 0.258823938 | 1.235758925 | 0.216548187 | 0.638232417 |
| 0.293976943 | -1.235711806 | 0.216565708 | 0.638237789 |
| 0.467420881 | -1.235667923 | 0.216582025 | 0.638239617 |
| 1.369219339 | 1.235601844 | 0.216606599 | 0.638262417 |
| 0.453006538 | 1.235562693 | 0.216621159 | 0.638262417 |
| 0.824962066 | 1.235371702 | 0.216692199 | 0.638425467 |
| 1.06991841 | -1.235061982 | 0.216807437 | 0.6387187 |
| 0.478594396 | -1.234983864 | 0.21683651 | 0.638758064 |
| 0.203918696 | -1.23483783 | 0.216890865 | 0.638871897 |
| 0.46258063 | -1.234674406 | 0.216951705 | 0.638980803 |
| 0.27813967 | -1.234645857 | 0.216962334 | 0.638980803 |
| 0.508465602 | 1.23461188 | 0.216974986 | 0.638980803 |
| 0.519817278 | -1.234537399 | 0.21700272 | 0.639016193 |
| 0.470582426 | 1.234448051 | 0.217035993 | 0.639041756 |
| 0.46467231 | -1.234419319 | 0.217046694 | 0.639041756 |
| 0.336575854 | -1.234387477 | 0.217058553 | 0.639041756 |
| 0.140182599 | 1.234268481 | 0.217102877 | 0.63906009 |
| 0.342079057 | -1.234245444 | 0.217111458 | 0.63906009 |
| 0.045393013 | -1.234232685 | 0.217116211 | 0.63906009 |

| | | | |
|---|---|---|---|
| 0.164812303 | 1.234201973 | 0.217127652 | 0.63906009 |
| 1.629750555 | 1.234126336 | 0.217155831 | 0.639071683 |
| 1.119575846 | -1.234107022 | 0.217163027 | 0.639071683 |
| 2.478329999 | -1.23390818 | 0.217237121 | 0.639243458 |
| 0.122856714 | 1.233745992 | 0.21729757 | 0.639300872 |
| 0.325044668 | -1.233729863 | 0.217303582 | 0.639300872 |
| 0.105117545 | -1.233729269 | 0.217303804 | 0.639300872 |
| 1.612533176 | -1.233664726 | 0.217327863 | 0.639325393 |
| 2.487464357 | -1.233462041 | 0.217403431 | 0.639501424 |
| 0.391426717 | -1.233275385 | 0.217473038 | 0.639659899 |
| 0.233431752 | 1.23306577 | 0.217551227 | 0.63984359 |
| 1.923408315 | -1.232994715 | 0.217577736 | 0.639875269 |
| 0.116793881 | -1.232909829 | 0.217609408 | 0.639880307 |
| 0.110886847 | 1.23288746 | 0.217617755 | 0.639880307 |
| 0.274375268 | 1.232860728 | 0.21762773 | 0.639880307 |
| 0.464582901 | -1.23282141 | 0.217642401 | 0.639880307 |
| 2.426484732 | -1.232705543 | 0.217685643 | 0.639961162 |
| 0.490215043 | 1.232591319 | 0.217728277 | 0.640040221 |
| 0.401150332 | -1.232511287 | 0.217758153 | 0.640081766 |
| 0.200339661 | 1.232453613 | 0.217779684 | 0.640098778 |
| 0.755924249 | 1.232390609 | 0.217803207 | 0.640121642 |
| 0.493189041 | 1.232296776 | 0.217838244 | 0.640178338 |
| 0.369644246 | -1.232190206 | 0.217878041 | 0.640240541 |
| 0.355240493 | -1.232126286 | 0.217901914 | 0.640240541 |
| 1.199527526 | 1.232113602 | 0.217906651 | 0.640240541 |
| 0.979320149 | -1.231922144 | 0.217978169 | 0.64036041 |
| 1.19013852 | 1.2318779 | 0.217994698 | 0.64036041 |
| 1.19013852 | 1.2318779 | 0.217994698 | 0.64036041 |
| 0.535848869 | 1.231833662 | 0.218011226 | 0.640362695 |
| 0.100019627 | 1.231732871 | 0.218048887 | 0.640425357 |
| 0.384956652 | -1.23169226 | 0.218064062 | 0.640425357 |
| 0.545684973 | -1.231591704 | 0.218101641 | 0.640467423 |
| 0.261529626 | -1.231546726 | 0.218118452 | 0.640467423 |
| 0.68513897 | -1.231527486 | 0.218125643 | 0.640467423 |
| 0.194715148 | -1.231413937 | 0.218168087 | 0.640545788 |
| 0.082563444 | 1.231312169 | 0.218206132 | 0.64061123 |
| 0.567532842 | 1.231247422 | 0.21823034 | 0.640631744 |
| 0.854333121 | -1.231160843 | 0.218262713 | 0.640631744 |
| 0.14068595 | 1.231119662 | 0.218278113 | 0.640631744 |
| 0.783799102 | 1.231113643 | 0.218280363 | 0.640631744 |
| 0.192900598 | 1.231051385 | 0.218303646 | 0.640631744 |
| 1.059273601 | -1.231040655 | 0.218307659 | 0.640631744 |
| 0.707092354 | -1.230907199 | 0.218357575 | 0.640731977 |
| 1.221061163 | 1.230826608 | 0.218387722 | 0.640774193 |
| 1.122557116 | -1.230446428 | 0.218529976 | 0.641093043 |

| | | | |
|---|---|---|---|
| 0.448811893 | 1.230388483 | 0.218551664 | 0.641093043 |
| 0.350549924 | -1.23033327 | 0.21857233 | 0.641093043 |
| 0.207905563 | 1.230293989 | 0.218587034 | 0.641093043 |
| 0.298421993 | -1.230283662 | 0.2185909 | 0.641093043 |
| 1.783302457 | -1.230283397 | 0.218590999 | 0.641093043 |
| 0.447089552 | 1.230210142 | 0.218618423 | 0.641127225 |
| 0.220729035 | 1.230071087 | 0.218670486 | 0.641193978 |
| 0.46963218 | -1.23002567 | 0.218687492 | 0.641193978 |
| 0.098757606 | -1.230022988 | 0.218688497 | 0.641193978 |
| 0.349357509 | -1.229899916 | 0.218734586 | 0.641220156 |
| 0.645863833 | 1.229899094 | 0.218734893 | 0.641220156 |
| 1.501710817 | -1.229872809 | 0.218744738 | 0.641220156 |
| 0.070398087 | 1.229787169 | 0.218776814 | 0.641255442 |
| 2.457426576 | -1.229756454 | 0.21878832 | 0.641255442 |
| 1.13289061 | 1.229453724 | 0.218901738 | 0.641541618 |
| 0.604261773 | 1.229174639 | 0.219006335 | 0.64177935 |
| 0.148879024 | 1.229133419 | 0.219021787 | 0.64177935 |
| 0.105331519 | 1.229110951 | 0.21903021 | 0.64177935 |
| 0.325995389 | -1.229014742 | 0.219066279 | 0.641810132 |
| 0.568067224 | 1.228964643 | 0.219085063 | 0.641810132 |
| 0.124709157 | -1.228956618 | 0.219088072 | 0.641810132 |
| 1.604508808 | -1.228894399 | 0.219111402 | 0.641832231 |
| 1.729860695 | -1.228508106 | 0.219256288 | 0.642210372 |
| 1.498713163 | 1.228339222 | 0.219319653 | 0.642335962 |
| 0.472630166 | 1.228309615 | 0.219330763 | 0.642335962 |
| 0.300667547 | 1.228218165 | 0.219365081 | 0.642390196 |
| 0.204785983 | -1.228155248 | 0.219388695 | 0.642413075 |
| 2.037476808 | -1.228025465 | 0.219437409 | 0.642509446 |
| 1.484518497 | -1.227823172 | 0.219513355 | 0.642685533 |
| 0.106103105 | -1.227692104 | 0.219562572 | 0.642783341 |
| 0.285928296 | -1.22743593 | 0.219658789 | 0.643018723 |
| 0.301394899 | 1.227285796 | 0.219715192 | 0.64313753 |
| 0.225942603 | -1.227122041 | 0.219776725 | 0.643271332 |
| 0.608564238 | 1.227039631 | 0.219807696 | 0.643315671 |
| 0.304935837 | 1.226934992 | 0.219847025 | 0.643384464 |
| 0.786019995 | -1.226701087 | 0.219934959 | 0.643595477 |
| 0.383592301 | 1.226621776 | 0.219964781 | 0.643626589 |
| 0.191750125 | 1.226588613 | 0.219977251 | 0.643626589 |
| 0.382088568 | -1.226374705 | 0.2200577 | 0.643815643 |
| 2.457872579 | 1.226088857 | 0.220165239 | 0.644083916 |
| 0.282866366 | 1.225964715 | 0.220211953 | 0.644174228 |
| 1.566444096 | -1.225880577 | 0.220243619 | 0.644220508 |
| 0.37199969 | -1.22580623 | 0.220271602 | 0.644251163 |
| 1.394136893 | 1.225768536 | 0.220285791 | 0.644251163 |
| 0.694178575 | -1.225633895 | 0.220336477 | 0.644353051 |

| | | | |
|---|---|---|---|
| 0.748432987 | -1.225520537 | 0.220379157 | 0.644422705 |
| 0.345591354 | -1.225486444 | 0.220391994 | 0.644422705 |
| 0.138292205 | 1.225403011 | 0.220423413 | 0.644468224 |
| 0.120312425 | -1.225245711 | 0.220482656 | 0.644595084 |
| 0.28466836 | 1.225200481 | 0.220499693 | 0.644598542 |
| 0.240651346 | -1.22509684 | 0.220538736 | 0.64464173 |
| 0.288761574 | 1.225026817 | 0.220565117 | 0.64464173 |
| 0.136640972 | 1.224956494 | 0.220591613 | 0.64464173 |
| 1.597521039 | -1.22492046 | 0.220605191 | 0.64464173 |
| 0.150822346 | -1.224911073 | 0.220608728 | 0.64464173 |
| 0.208691531 | 1.224861161 | 0.220627536 | 0.64464173 |
| 0.650314462 | -1.224832425 | 0.220638365 | 0.64464173 |
| 0.36114891 | -1.224824616 | 0.220641308 | 0.64464173 |
| 1.450776313 | -1.224747157 | 0.2206705 | 0.644647176 |
| 0.134078671 | -1.224735529 | 0.220674883 | 0.644647176 |
| 1.242060231 | 1.224424961 | 0.220791958 | 0.644942843 |
| 0.742003953 | -1.224146263 | 0.220897057 | 0.645203486 |
| 1.581539413 | 1.224073092 | 0.220924656 | 0.645237745 |
| 1.38044896 | 1.2240152 | 0.220946494 | 0.645255174 |
| 0.698747172 | -1.223879401 | 0.220997725 | 0.645358437 |
| 0.189358735 | 1.223695764 | 0.221067018 | 0.645514423 |
| 0.111586706 | -1.223630877 | 0.221091506 | 0.645539566 |
| 0.194735287 | 1.223422806 | 0.221170044 | 0.645683105 |
| 1.573676368 | -1.223386408 | 0.221183785 | 0.645683105 |
| 0.264241617 | -1.223374422 | 0.22118831 | 0.645683105 |
| 0.621161855 | -1.223270784 | 0.221227438 | 0.645750964 |
| 1.061230411 | 1.223125544 | 0.221282282 | 0.645836162 |
| 0.144616597 | 1.223080181 | 0.221299413 | 0.645836162 |
| 1.212957202 | -1.223067295 | 0.22130428 | 0.645836162 |
| 0.383333391 | 1.222856852 | 0.221383768 | 0.646021764 |
| 2.006785799 | -1.222781415 | 0.221412267 | 0.646058558 |
| 2.699660131 | 1.222694599 | 0.221445068 | 0.646107899 |
| 0.141548214 | -1.222559875 | 0.221495976 | 0.64621006 |
| 0.381412962 | -1.222303429 | 0.221592903 | 0.646446456 |
| 0.104242539 | -1.222228249 | 0.221621324 | 0.646482981 |
| 0.500366238 | 1.222140322 | 0.221654567 | 0.646533567 |
| 0.450780551 | 1.222004964 | 0.22170575 | 0.646615652 |
| 0.215908256 | -1.221981782 | 0.221714516 | 0.646615652 |
| 2.473090511 | -1.221722045 | 0.221812757 | 0.646832221 |
| 0.402381532 | 1.221701331 | 0.221820593 | 0.646832221 |
| 0.197571554 | 1.221463863 | 0.22191044 | 0.64704781 |
| 0.606635769 | 1.221077447 | 0.222056698 | 0.647424281 |
| 0.245879294 | -1.220979405 | 0.222093818 | 0.647424281 |
| 0.118527883 | 1.220977873 | 0.222094398 | 0.647424281 |
| 0.660003829 | -1.220904267 | 0.222122269 | 0.647424281 |

| | | | |
|---|---|---|---|
| 0.969563489 | -1.220894955 | 0.222125795 | 0.647424281 |
| 0.094557182 | -1.220870394 | 0.222135096 | 0.647424281 |
| 0.44088648 | 1.220674462 | 0.222209301 | 0.647564228 |
| 0.405413711 | -1.220626465 | 0.222227481 | 0.647564228 |
| 1.183850197 | -1.220617457 | 0.222230894 | 0.647564228 |
| 2.448888368 | 1.220512846 | 0.222270523 | 0.647608696 |
| 0.33554655 | 1.220491528 | 0.222278599 | 0.647608696 |
| 0.865807328 | 1.22045104 | 0.222293939 | 0.647608696 |
| 2.509914683 | 1.22039774 | 0.222314134 | 0.647621125 |
| 0.174882935 | 1.220242359 | 0.222373014 | 0.647746238 |
| 0.958134576 | 1.220125647 | 0.222417248 | 0.647828673 |
| 0.194765741 | -1.22006189 | 0.222441414 | 0.647848192 |
| 0.650899679 | 1.219993278 | 0.222467423 | 0.647848192 |
| 0.960647729 | 1.219981861 | 0.222471751 | 0.647848192 |
| 0.279906242 | 1.219869546 | 0.222514332 | 0.647905664 |
| 0.08582614 | 1.219810906 | 0.222536566 | 0.647905664 |
| 0.254843433 | -1.219803713 | 0.222539294 | 0.647905664 |
| 0.251101171 | 1.219735694 | 0.222565086 | 0.64793436 |
| 0.836417604 | -1.219683205 | 0.222584991 | 0.647945912 |
| 1.179893216 | 1.219513122 | 0.222649499 | 0.648048077 |
| 0.385106416 | -1.21950662 | 0.222651965 | 0.648048077 |
| 0.213844097 | -1.219134688 | 0.222793076 | 0.648403797 |
| 0.294343268 | 1.21900806 | 0.222841133 | 0.648403797 |
| 1.461984186 | -1.218986928 | 0.222849154 | 0.648403797 |
| 1.423373068 | 1.218982955 | 0.222850662 | 0.648403797 |
| 0.235470249 | -1.218974373 | 0.222853919 | 0.648403797 |
| 1.57327811 | -1.218825799 | 0.222910317 | 0.64852148 |
| 0.113178666 | 1.218777477 | 0.222928662 | 0.648528445 |
| 0.39345729 | 1.218617807 | 0.222989287 | 0.648658399 |
| 0.401865485 | -1.218400761 | 0.223071716 | 0.648851755 |
| 1.235312664 | -1.218325793 | 0.223100192 | 0.648888162 |
| 1.539638352 | -1.218197198 | 0.223149044 | 0.648983822 |
| 2.08391086 | -1.218094895 | 0.223187914 | 0.64905044 |
| 0.128847584 | -1.217988825 | 0.223228219 | 0.649090731 |
| 0.784274891 | -1.217933724 | 0.223249159 | 0.649090731 |
| 0.504483689 | -1.2179324 | 0.223249663 | 0.649090731 |
| 0.735338176 | -1.217857038 | 0.223278305 | 0.649127587 |
| 1.524034519 | -1.217789193 | 0.223304092 | 0.649134542 |
| 0.134589272 | 1.21773578 | 0.223324396 | 0.649134542 |
| 1.420700967 | 1.217724736 | 0.223328594 | 0.649134542 |
| 0.337185334 | -1.217460345 | 0.223429115 | 0.649379426 |
| 0.886934761 | 1.217404961 | 0.223450176 | 0.649379426 |
| 0.317928855 | -1.217377133 | 0.223460759 | 0.649379426 |
| 2.508578406 | 1.217332692 | 0.223477661 | 0.649382127 |
| 0.469721288 | 1.217249473 | 0.223509312 | 0.649427686 |

| | | | |
|---|---|---|---|
| 0.057786867 | -1.217189628 | 0.223532076 | 0.649430769 |
| 1.419929579 | 1.217139832 | 0.223551018 | 0.649430769 |
| 0.319161177 | 1.21712071 | 0.223558292 | 0.649430769 |
| 0.407308468 | -1.217008628 | 0.223600933 | 0.649477262 |
| 0.215207611 | -1.216994666 | 0.223606245 | 0.649477262 |
| 0.943665889 | -1.216878814 | 0.223650327 | 0.649480394 |
| 0.097341499 | 1.216864145 | 0.22365591 | 0.649480394 |
| 0.272496443 | 1.216861153 | 0.223657048 | 0.649480394 |
| 0.402306901 | -1.216804302 | 0.223678683 | 0.649480394 |
| 1.15376176 | -1.216781937 | 0.223687194 | 0.649480394 |
| 0.25654017 | -1.216732335 | 0.223706072 | 0.649488824 |
| 0.469866808 | 1.216541825 | 0.223778588 | 0.649605965 |
| 0.841547289 | -1.21652862 | 0.223783615 | 0.649605965 |
| 0.255843806 | -1.216474887 | 0.223804072 | 0.649605965 |
| 0.099002949 | 1.216458452 | 0.223810329 | 0.649605965 |
| 0.130359742 | 1.21617444 | 0.223918478 | 0.649873474 |
| 1.038413924 | 1.215884507 | 0.224028921 | 0.650100408 |
| 0.184842511 | -1.215881813 | 0.224029947 | 0.650100408 |
| 0.379055695 | 1.215843253 | 0.224044639 | 0.650100408 |
| 1.97931911 | 1.215491909 | 0.224178533 | 0.650442503 |
| 0.202513161 | -1.215319694 | 0.224244183 | 0.650586557 |
| 0.046122941 | 1.215092404 | 0.22433085 | 0.65079156 |
| 0.141214368 | 1.214986742 | 0.224371148 | 0.650862024 |
| 0.2777436 | 1.214816437 | 0.22443611 | 0.651004022 |
| 1.870555667 | 1.214263708 | 0.22464704 | 0.651569363 |
| 2.46771569 | 1.214006357 | 0.224745297 | 0.651807852 |
| 0.098869058 | 1.213919494 | 0.224778468 | 0.651857557 |
| 0.35827275 | 1.213781069 | 0.224831337 | 0.651915271 |
| 0.953398267 | 1.213729479 | 0.224851044 | 0.651915271 |
| 0.31900048 | 1.213729182 | 0.224851157 | 0.651915271 |
| 1.160106385 | 1.213699472 | 0.224862506 | 0.651915271 |
| 0.170672321 | 1.213617994 | 0.224893632 | 0.651959024 |
| 0.17468601 | -1.213435893 | 0.22496321 | 0.652088139 |
| 0.519833318 | 1.213417478 | 0.224970247 | 0.652088139 |
| 0.114777458 | 1.213318927 | 0.225007909 | 0.652150811 |
| 0.33937412 | 1.213208507 | 0.225050112 | 0.652214184 |
| 0.280521772 | -1.21317778 | 0.225061858 | 0.652214184 |
| 0.195729512 | 1.212938858 | 0.225153198 | 0.652432379 |
| 0.160279803 | -1.212673688 | 0.225254603 | 0.652679708 |
| 0.307105013 | 1.212506645 | 0.2253185 | 0.652818328 |
| 0.158193572 | 1.212418612 | 0.22535218 | 0.652869384 |
| 0.121353267 | 1.212371853 | 0.22537007 | 0.652874694 |
| 0.133042472 | -1.212260088 | 0.225412837 | 0.65295206 |
| 0.674905445 | 1.212182341 | 0.22544259 | 0.652976154 |
| 0.202989294 | 1.212113807 | 0.225468819 | 0.652976154 |

| | | | |
|---|---|---|---|
| 0.456975978 | -1.21211246 | 0.225469335 | 0.652976154 |
| 1.589445851 | -1.211999682 | 0.225512502 | 0.653054652 |
| 0.576739953 | -1.211916417 | 0.225544377 | 0.653082688 |
| 0.751793545 | -1.211890474 | 0.225554309 | 0.653082688 |
| 2.464352177 | -1.211751708 | 0.225607439 | 0.653108377 |
| 1.203274654 | -1.211751673 | 0.225607453 | 0.653108377 |
| 1.054403274 | -1.211676564 | 0.225636214 | 0.653108377 |
| 0.08585718 | -1.211646456 | 0.225647744 | 0.653108377 |
| 1.104675042 | 1.211624263 | 0.225656242 | 0.653108377 |
| 0.277342837 | -1.211615595 | 0.225659562 | 0.653108377 |
| 0.089298955 | 1.211384456 | 0.225748094 | 0.653318101 |
| 0.219182979 | -1.211273227 | 0.225790706 | 0.653394913 |
| 0.929562476 | 1.211150135 | 0.22583787 | 0.653452042 |
| 0.533995031 | 1.211137812 | 0.225842592 | 0.653452042 |
| 0.143628982 | 1.210957255 | 0.225911787 | 0.653605739 |
| 0.135604798 | 1.210694732 | 0.226012422 | 0.653850367 |
| 0.629995232 | -1.210610239 | 0.226044818 | 0.653897562 |
| 1.207021244 | 1.210553536 | 0.226066561 | 0.653913933 |
| 0.728509719 | 1.210245299 | 0.226184781 | 0.654209348 |
| 0.108863665 | 1.210094084 | 0.226242793 | 0.654330593 |
| 0.48538126 | -1.209891727 | 0.226320442 | 0.654488804 |
| 0.222449841 | 1.209787431 | 0.22636047 | 0.654488804 |
| 0.301638261 | -1.20970099 | 0.22639365 | 0.654488804 |
| 0.640848642 | -1.209699382 | 0.226394267 | 0.654488804 |
| 0.281109095 | -1.209698228 | 0.22639471 | 0.654488804 |
| 1.533257482 | -1.209660078 | 0.226409355 | 0.654488804 |
| 0.246823148 | -1.209657933 | 0.226410178 | 0.654488804 |
| 0.822286383 | 1.209528075 | 0.226460032 | 0.654506387 |
| 0.155748388 | 1.20952358 | 0.226461758 | 0.654506387 |
| 0.141009232 | 1.209471037 | 0.226481932 | 0.654506387 |
| 0.26123679 | 1.209434882 | 0.226495814 | 0.654506387 |
| 0.152058733 | 1.209432445 | 0.22649675 | 0.654506387 |
| 0.237729053 | -1.209309652 | 0.226543904 | 0.654596124 |
| 0.314152408 | 1.209170043 | 0.226597524 | 0.65470453 |
| 0.463918136 | 1.208927117 | 0.226690847 | 0.654908363 |
| 0.745131466 | 1.208902546 | 0.226700288 | 0.654908363 |
| 1.039480439 | 1.208564156 | 0.226830334 | 0.655213787 |
| 0.337297433 | 1.208523032 | 0.226846142 | 0.655213787 |
| 0.167709555 | 1.208501659 | 0.226854358 | 0.655213787 |
| 0.218045976 | 1.208446206 | 0.226875676 | 0.655228813 |
| 0.337662321 | -1.208397647 | 0.226894344 | 0.655236185 |
| 0.384871026 | -1.208267044 | 0.22694456 | 0.655264865 |
| 0.30274113 | -1.208231205 | 0.226958342 | 0.655264865 |
| 0.205826981 | -1.208205346 | 0.226968286 | 0.655264865 |
| 1.954851113 | -1.208204161 | 0.226968741 | 0.655264865 |

| | | | |
| --- | --- | --- | --- |
| 0.651840455 | 1.208105489 | 0.227006689 | 0.655327886 |
| 0.581510964 | -1.207888893 | 0.227090002 | 0.655479929 |
| 0.443402013 | -1.20788474 | 0.2270916 | 0.655479929 |
| 1.064950178 | 1.207833065 | 0.22711148 | 0.655490776 |
| 0.240805729 | -1.207788588 | 0.227128592 | 0.655493633 |
| 0.955516261 | 1.207470257 | 0.227251093 | 0.655766334 |
| 0.420981961 | 1.207456181 | 0.227256511 | 0.655766334 |
| 1.111079402 | -1.207417317 | 0.22727147 | 0.655766334 |
| 0.096333762 | 1.207361149 | 0.227293091 | 0.655782181 |
| 0.580782033 | -1.206971945 | 0.227442949 | 0.656161462 |
| 0.145234556 | 1.206894821 | 0.227472652 | 0.656161462 |
| 1.078975861 | -1.20689401 | 0.227472965 | 0.656161462 |
| 0.421805785 | 1.206824933 | 0.227499572 | 0.656191657 |
| 0.160604586 | -1.206775731 | 0.227518525 | 0.656199771 |
| 0.669108206 | 1.206732666 | 0.227535114 | 0.65620107 |
| 0.74195475 | -1.206654744 | 0.227565135 | 0.656241098 |
| 0.626559376 | -1.206491803 | 0.227627918 | 0.656375595 |
| 0.139982054 | 1.206412631 | 0.227658428 | 0.656397288 |
| 0.204307302 | -1.20631643 | 0.227695505 | 0.656397288 |
| 1.208493908 | -1.206242121 | 0.227724147 | 0.656397288 |
| 0.344325423 | 1.206231142 | 0.227728379 | 0.656397288 |
| 0.767377209 | -1.206221892 | 0.227731945 | 0.656397288 |
| 0.680272759 | -1.206220953 | 0.227732307 | 0.656397288 |
| 0.359926083 | -1.206148059 | 0.227760407 | 0.656398754 |
| 0.088949548 | -1.206135874 | 0.227765105 | 0.656398754 |
| 0.079012644 | -1.205966573 | 0.227830379 | 0.656516699 |
| 1.446460205 | 1.205945967 | 0.227838325 | 0.656516699 |
| 0.279768445 | 1.20581611 | 0.227888402 | 0.656614461 |
| 0.401864074 | -1.205714257 | 0.227927686 | 0.656681113 |
| 0.187794991 | -1.205461439 | 0.228025216 | 0.656867225 |
| 1.046809245 | -1.205458422 | 0.22802638 | 0.656867225 |
| 1.576562245 | 1.205421174 | 0.228040752 | 0.656867225 |
| 1.110743812 | 1.205239693 | 0.228110783 | 0.656997785 |
| 0.282525657 | 1.205208823 | 0.228122697 | 0.656997785 |
| 0.538411106 | -1.2051781 | 0.228134555 | 0.656997785 |
| 0.751948328 | 1.205006086 | 0.228200952 | 0.657142455 |
| 0.258578504 | -1.204834376 | 0.228267247 | 0.65716687 |
| 0.562820377 | -1.204799986 | 0.228280525 | 0.65716687 |
| 0.157680828 | -1.204781503 | 0.228287662 | 0.65716687 |
| 0.64090297 | -1.204776094 | 0.228289751 | 0.65716687 |
| 0.283307429 | -1.204741249 | 0.228303207 | 0.65716687 |
| 0.27964362 | -1.204732952 | 0.228306411 | 0.65716687 |
| 0.306963035 | -1.204550494 | 0.228376878 | 0.657323171 |
| 0.2606593 | -1.20448973 | 0.228400349 | 0.657344191 |
| 0.194169589 | -1.204359413 | 0.228450692 | 0.657442543 |

| | | | |
|---|---|---|---|
| 0.259268475 | -1.204239078 | 0.228497186 | 0.657529803 |
| 0.427099153 | -1.204177169 | 0.228521109 | 0.657552104 |
| 0.270075318 | 1.204025489 | 0.228579727 | 0.657674229 |
| 0.306745807 | -1.203880662 | 0.228635707 | 0.657788748 |
| 0.296599413 | -1.203816092 | 0.228660669 | 0.657814014 |
| 0.171674732 | -1.203718038 | 0.228698578 | 0.657834978 |
| 0.619376346 | -1.203713545 | 0.228700315 | 0.657834978 |
| 0.48648493 | -1.203584957 | 0.228750037 | 0.657922929 |
| 0.120421283 | 1.203550774 | 0.228763255 | 0.657922929 |
| 0.365621978 | -1.203292501 | 0.22886315 | 0.658163669 |
| 0.73966409 | 1.203186915 | 0.228903997 | 0.658234579 |
| 0.346272695 | -1.203121546 | 0.228929289 | 0.658260751 |
| 0.172776167 | 1.202933668 | 0.22900199 | 0.658423232 |
| 0.176743126 | 1.202876141 | 0.229024254 | 0.658440683 |
| 0.163974604 | 1.202765228 | 0.229067184 | 0.658517541 |
| 0.446736562 | -1.202529679 | 0.229158374 | 0.658733116 |
| 1.083975244 | -1.202323895 | 0.229238062 | 0.658915598 |
| 0.246150681 | -1.202239361 | 0.229270803 | 0.658957875 |
| 0.214553744 | 1.202202231 | 0.229285185 | 0.658957875 |
| 0.276344475 | 1.201987574 | 0.229368343 | 0.659073818 |
| 0.25027456 | -1.20195878 | 0.229379499 | 0.659073818 |
| 0.552179621 | 1.201940638 | 0.229386528 | 0.659073818 |
| 1.58704748 | -1.201918079 | 0.229395269 | 0.659073818 |
| 0.634560179 | -1.201882853 | 0.229408919 | 0.659073818 |
| 0.220501596 | -1.201729228 | 0.229468453 | 0.659073818 |
| 0.396657705 | 1.201710774 | 0.229475606 | 0.659073818 |
| 2.514342016 | -1.201661409 | 0.229494739 | 0.659073818 |
| 0.54001756 | -1.201650665 | 0.229498903 | 0.659073818 |
| 0.546732424 | 1.201644939 | 0.229501123 | 0.659073818 |
| 0.145900437 | 1.2016019 | 0.229517805 | 0.659073818 |
| 0.236439093 | 1.201596109 | 0.22952005 | 0.659073818 |
| 0.222654589 | -1.201505798 | 0.229555059 | 0.659091206 |
| 0.435578815 | -1.201496853 | 0.229558527 | 0.659091206 |
| 0.502899991 | 1.201367604 | 0.229608637 | 0.65918853 |
| 0.175832648 | -1.201266391 | 0.229647883 | 0.659190677 |
| 0.143553035 | 1.201250567 | 0.229654019 | 0.659190677 |
| 0.445211635 | -1.201217047 | 0.229667018 | 0.659190677 |
| 0.154250056 | -1.201198433 | 0.229674237 | 0.659190677 |
| 0.349700784 | 1.201122367 | 0.229703738 | 0.659228812 |
| 0.312109048 | 1.200992416 | 0.229754143 | 0.659326931 |
| 0.106330147 | 1.200856063 | 0.22980704 | 0.659432186 |
| 2.512430401 | 1.200726697 | 0.229857235 | 0.659485046 |
| 0.578249422 | -1.200724977 | 0.229857902 | 0.659485046 |
| 0.437200455 | -1.200612161 | 0.229901682 | 0.659533736 |
| 0.258327828 | 1.200597643 | 0.229907316 | 0.659533736 |

| | | | |
| --- | --- | --- | --- |
| 1.106147237 | 1.20052212 | 0.229936627 | 0.659565006 |
| 0.409268909 | -1.200485964 | 0.229950661 | 0.659565006 |
| 1.519105302 | 1.200437803 | 0.229969355 | 0.659572095 |
| 0.696105509 | 1.200331986 | 0.230010432 | 0.659643376 |
| 0.137598708 | -1.200264886 | 0.230036482 | 0.659671554 |
| 0.677151636 | -1.200098947 | 0.230100915 | 0.659809788 |
| 0.470660763 | -1.199943056 | 0.230161457 | 0.659936848 |
| 0.354741239 | 1.199853335 | 0.230196306 | 0.659990227 |
| 0.097544729 | 1.199721725 | 0.230247433 | 0.660075363 |
| 0.401274965 | -1.199693316 | 0.23025847 | 0.660075363 |
| 0.594305514 | -1.199538932 | 0.230318456 | 0.660200774 |
| 0.260257816 | -1.199455762 | 0.230350776 | 0.660227066 |
| 0.209068435 | -1.199427109 | 0.230361912 | 0.660227066 |
| 0.791995511 | 1.199389975 | 0.230376344 | 0.660227066 |
| 0.06581926 | 1.19931129 | 0.230406927 | 0.660239829 |
| 0.468776888 | -1.199278486 | 0.230419678 | 0.660239829 |
| 0.192641304 | -1.199253182 | 0.230429514 | 0.660239829 |
| 0.090698532 | -1.199146802 | 0.230470868 | 0.660311786 |
| 2.040487081 | -1.198954291 | 0.230545719 | 0.660455669 |
| 0.452767965 | 1.198934086 | 0.230553576 | 0.660455669 |
| 0.428764382 | 1.198644805 | 0.230666088 | 0.660721544 |
| 1.46941345 | -1.198605328 | 0.230681446 | 0.660721544 |
| 0.13088304 | -1.198570124 | 0.230695141 | 0.660721544 |
| 0.106585954 | -1.198514781 | 0.230716672 | 0.660736667 |
| 2.508084349 | -1.19845616 | 0.23073948 | 0.660755444 |
| 0.144504213 | -1.198314366 | 0.230794656 | 0.6608669 |
| 0.353980093 | 1.19819113 | 0.230842618 | 0.660943007 |
| 2.470956065 | -1.198150078 | 0.230858596 | 0.660943007 |
| 0.357939682 | 1.198120773 | 0.230870003 | 0.660943007 |
| 0.214265591 | 1.198076059 | 0.230887408 | 0.660946296 |
| 0.628161949 | 1.19799749 | 0.230917994 | 0.660987314 |
| 0.61335777 | -1.197742769 | 0.231017174 | 0.661224657 |
| 0.111280492 | 1.197689926 | 0.231037753 | 0.661237009 |
| 0.975273575 | 1.197524511 | 0.23110218 | 0.661374845 |
| 0.291806295 | -1.19732505 | 0.231179884 | 0.661550657 |
| 0.168582036 | 1.197248248 | 0.231209809 | 0.661561135 |
| 0.628128432 | -1.197227341 | 0.231217956 | 0.661561135 |
| 1.121472584 | 1.197152915 | 0.231246958 | 0.661561135 |
| 1.108126121 | -1.197148622 | 0.231248631 | 0.661561135 |
| 0.066877666 | -1.197054186 | 0.231285435 | 0.66156234 |
| 0.172303133 | -1.196973135 | 0.231317026 | 0.66156234 |
| 0.597430326 | 1.1968907 | 0.231349159 | 0.66156234 |
| 1.461002359 | -1.196864546 | 0.231359355 | 0.66156234 |
| 0.632057247 | 1.196832819 | 0.231371724 | 0.66156234 |
| 1.49356956 | 1.19683178 | 0.231372129 | 0.66156234 |

| | | | |
|---|---|---|---|
| 0.694575537 | 1.19682134 | 0.231376199 | 0.66156234 |
| 0.285056156 | 1.196813581 | 0.231379224 | 0.66156234 |
| 0.4424426 | -1.196607702 | 0.231459497 | 0.661709486 |
| 0.440621259 | 1.19659811 | 0.231463237 | 0.661709486 |
| 0.422092338 | -1.196491911 | 0.231504654 | 0.661781354 |
| 0.597545776 | 1.196207422 | 0.231615625 | 0.662019799 |
| 0.253415514 | -1.19619459 | 0.231620632 | 0.662019799 |
| 0.283496818 | -1.196035698 | 0.231682629 | 0.66213223 |
| 1.901103238 | 1.195959813 | 0.231712242 | 0.66213223 |
| 0.272283793 | 1.195929951 | 0.231723896 | 0.66213223 |
| 1.464920768 | 1.195926841 | 0.23172511 | 0.66213223 |
| 0.507056834 | -1.195826681 | 0.231764202 | 0.662197394 |
| 0.083097411 | 1.195752834 | 0.231793027 | 0.662220573 |
| 0.23229436 | -1.195666342 | 0.231826791 | 0.662220573 |
| 0.161840982 | -1.195662523 | 0.231828282 | 0.662220573 |
| 0.525651633 | 1.195639002 | 0.231837465 | 0.662220573 |
| 0.511440011 | 1.19549975 | 0.231891834 | 0.662311085 |
| 0.773926025 | -1.195474402 | 0.231901732 | 0.662311085 |
| 0.419724494 | -1.195066709 | 0.232060968 | 0.662677287 |
| 0.093983999 | -1.195032431 | 0.232074359 | 0.662677287 |
| 0.1814105 | 1.195020937 | 0.23207885 | 0.662677287 |
| 2.490225796 | 1.194894268 | 0.232128343 | 0.662739186 |
| 0.117878494 | 1.194882019 | 0.232133129 | 0.662739186 |
| 0.153469353 | -1.194809933 | 0.232161298 | 0.662773071 |
| 2.017612328 | -1.1946492 | 0.232224118 | 0.662803426 |
| 0.690112423 | 1.19464674 | 0.23222508 | 0.662803426 |
| 3.263808608 | 1.194591567 | 0.232246646 | 0.662803426 |
| 0.163710323 | 1.194580818 | 0.232250848 | 0.662803426 |
| 0.673130276 | -1.194574182 | 0.232253441 | 0.662803426 |
| 0.574844932 | 1.194438121 | 0.232306632 | 0.662908693 |
| 0.659880119 | -1.194360101 | 0.232337137 | 0.662924577 |
| 0.997730703 | 1.194340481 | 0.232344809 | 0.662924577 |
| 0.379625137 | -1.194088647 | 0.232443294 | 0.663159037 |
| 0.277073511 | 1.193862277 | 0.232531846 | 0.663365126 |
| 0.133457846 | 1.193781654 | 0.23256339 | 0.663381241 |
| 0.308726721 | 1.193749946 | 0.232575797 | 0.663381241 |
| 0.588760806 | 1.193722739 | 0.232586443 | 0.663381241 |
| 0.298648627 | 1.193650746 | 0.232614615 | 0.663415054 |
| 0.66839015 | 1.193569687 | 0.232646337 | 0.663458988 |
| 0.570050628 | -1.193493752 | 0.232676058 | 0.663497205 |
| 0.192111993 | 1.193392931 | 0.232715522 | 0.663547509 |
| 0.416726462 | 1.193355336 | 0.232730239 | 0.663547509 |
| 0.394490175 | 1.193304032 | 0.232750324 | 0.663547509 |
| 2.507732156 | -1.19327961 | 0.232759885 | 0.663547509 |
| 0.533931503 | -1.193175881 | 0.232800498 | 0.663547509 |

| | | | |
|---|---|---|---|
| 0.201744163 | -1.193152433 | 0.23280968 | 0.663547509 |
| 1.144715724 | -1.193141824 | 0.232813834 | 0.663547509 |
| 0.280051394 | 1.193108 | 0.232827079 | 0.663547509 |
| 0.148871724 | -1.193073522 | 0.23284058 | 0.663547509 |
| 0.616736041 | 1.192982178 | 0.232876353 | 0.663602941 |
| 0.543506163 | -1.192868416 | 0.232920911 | 0.663683396 |
| 0.590983247 | -1.192788901 | 0.232952058 | 0.663725632 |
| 0.119359806 | 1.19267602 | 0.232996281 | 0.663790872 |
| 0.691670662 | 1.192647109 | 0.233007608 | 0.663790872 |
| 0.189698566 | -1.19240111 | 0.233104005 | 0.664018962 |
| 0.299343681 | 1.192243762 | 0.233165679 | 0.664026823 |
| 1.966278426 | 1.192239455 | 0.233167367 | 0.664026823 |
| 0.163400852 | -1.192179929 | 0.233190702 | 0.664026823 |
| 0.128351911 | -1.192152401 | 0.233201493 | 0.664026823 |
| 0.460292843 | -1.192148234 | 0.233203127 | 0.664026823 |
| 0.073170326 | -1.192144076 | 0.233204757 | 0.664026823 |
| 3.077102918 | -1.192069006 | 0.233234189 | 0.664064121 |
| 1.48758877 | 1.191970129 | 0.233272958 | 0.664127997 |
| 0.269554373 | -1.191896168 | 0.233301961 | 0.664144784 |
| 0.447982497 | -1.191868054 | 0.233312986 | 0.664144784 |
| 0.589895858 | -1.191819509 | 0.233332025 | 0.664144784 |
| 0.197886937 | -1.191763276 | 0.233354079 | 0.664144784 |
| 0.246644447 | 1.191668734 | 0.233391162 | 0.664144784 |
| 0.129424909 | 1.191645418 | 0.233400308 | 0.664144784 |
| 0.6653361 | 1.191635372 | 0.233404249 | 0.664144784 |
| 0.446330092 | 1.191581136 | 0.233425525 | 0.664144784 |
| 0.427764127 | -1.191580261 | 0.233425869 | 0.664144784 |
| 0.201054327 | 1.191432233 | 0.233483946 | 0.664221248 |
| 1.504831297 | -1.191428483 | 0.233485417 | 0.664221248 |
| 1.392788887 | 1.191333354 | 0.233522745 | 0.664272878 |
| 0.258271289 | -1.191298961 | 0.233536242 | 0.664272878 |
| 0.885388207 | -1.191127288 | 0.233603619 | 0.664384193 |
| 0.252326938 | -1.191115979 | 0.233608058 | 0.664384193 |
| 0.110716397 | 1.190973588 | 0.233663954 | 0.664423683 |
| 0.102685734 | 1.190972819 | 0.233664256 | 0.664423683 |
| 2.037306923 | 1.190950138 | 0.23367316 | 0.664423683 |
| 0.786979492 | 1.190878312 | 0.23370136 | 0.664423683 |
| 0.157221174 | 1.190872474 | 0.233703652 | 0.664423683 |
| 2.019094955 | -1.190741231 | 0.233755186 | 0.664523728 |
| 0.664825724 | 1.190660553 | 0.23378687 | 0.664567332 |
| 0.261700579 | -1.190601357 | 0.233810119 | 0.664586955 |
| 0.624319673 | 1.190470797 | 0.233861401 | 0.664686254 |
| 0.367860295 | 1.190365392 | 0.233902809 | 0.664757474 |
| 0.113788215 | -1.190222 | 0.233959148 | 0.664871116 |
| 0.725894962 | 1.190012623 | 0.234041431 | 0.66497299 |

| | | | |
|---|---|---|---|
| 0.179252095 | -1.190011182 | 0.234041997 | 0.66497299 |
| 0.328783357 | -1.190005928 | 0.234044062 | 0.66497299 |
| 1.995319868 | 1.189564374 | 0.234217655 | 0.665419708 |
| 0.190838098 | 1.189497306 | 0.23424403 | 0.665428845 |
| 2.494965048 | -1.189472962 | 0.234253605 | 0.665428845 |
| 0.277732525 | 1.189274161 | 0.2343318 | 0.665531557 |
| 0.349981083 | 1.189247731 | 0.234342197 | 0.665531557 |
| 2.548279287 | -1.189224098 | 0.234351494 | 0.665531557 |
| 0.206220586 | -1.189201709 | 0.234360302 | 0.665531557 |
| 0.077055899 | -1.189172972 | 0.234371608 | 0.665531557 |
| 0.216272851 | -1.189121843 | 0.234391724 | 0.665542197 |
| 1.151809409 | 1.189039576 | 0.234424094 | 0.665587626 |
| 1.124738686 | 1.188858705 | 0.234495273 | 0.66574323 |
| 0.262324724 | -1.188794286 | 0.234520627 | 0.665768724 |
| 0.152543454 | 1.188666035 | 0.234571111 | 0.665828563 |
| 1.538137737 | 1.188657532 | 0.234574459 | 0.665828563 |
| 1.518737919 | -1.188577171 | 0.234606096 | 0.665863551 |
| 0.441129722 | -1.188543025 | 0.23461954 | 0.665863551 |
| 2.021651611 | -1.188405306 | 0.234673767 | 0.665970965 |
| 0.617239818 | 1.188307739 | 0.23471219 | 0.666033516 |
| 0.669472861 | -1.188240475 | 0.234738681 | 0.666062203 |
| 0.65261902 | 1.188126551 | 0.234783555 | 0.666096171 |
| 0.365162753 | -1.18811055 | 0.234789858 | 0.666096171 |
| 0.072704715 | -1.188071244 | 0.234805342 | 0.666096171 |
| 0.348529655 | 1.188043723 | 0.234816184 | 0.666096171 |
| 1.945555733 | 1.187985111 | 0.234839276 | 0.6661152 |
| 0.619520782 | -1.187881144 | 0.23488024 | 0.666184916 |
| 0.285099763 | -1.187730877 | 0.234939455 | 0.66627553 |
| 1.9648532 | 1.187716902 | 0.234944962 | 0.66627553 |
| 0.511196992 | -1.187555928 | 0.23500841 | 0.666408978 |
| 0.267616186 | -1.187311244 | 0.235104875 | 0.666636027 |
| 0.732661066 | 1.187188632 | 0.235153224 | 0.666726623 |
| 0.555622736 | -1.187040063 | 0.235211818 | 0.666846253 |
| 0.156707967 | 1.186919569 | 0.235259347 | 0.666860946 |
| 0.241893066 | 1.186903218 | 0.235265798 | 0.666860946 |
| 0.45952869 | 1.18686865 | 0.235279435 | 0.666860946 |
| 0.25819417 | 1.186860607 | 0.235282608 | 0.666860946 |
| 0.621865294 | -1.186680309 | 0.235353745 | 0.666981355 |
| 0.289877166 | 1.186669779 | 0.2353579 | 0.666981355 |
| 0.332528223 | -1.186587706 | 0.235390288 | 0.667026646 |
| 0.106353047 | 1.186482014 | 0.235432 | 0.667098353 |
| 0.242852658 | -1.186375538 | 0.235474028 | 0.66710259 |
| 0.229226256 | 1.186262847 | 0.235518514 | 0.66710259 |
| 2.466042776 | -1.18625093 | 0.235523219 | 0.66710259 |
| 0.268619633 | 1.186244041 | 0.235525939 | 0.66710259 |

| | | | |
| --- | --- | --- | --- |
| 0.499672686 | -1.186200609 | 0.235543086 | 0.66710259 |
| 0.361828995 | -1.186193409 | 0.235545928 | 0.66710259 |
| 0.405386757 | 1.186187278 | 0.235548349 | 0.66710259 |
| 0.534581638 | 1.186136837 | 0.235568265 | 0.667112525 |
| 0.145589511 | 1.186088299 | 0.235587431 | 0.667120335 |
| 0.386878045 | -1.18600444 | 0.235620546 | 0.667167641 |
| 0.539152662 | 1.185810294 | 0.235697225 | 0.667338286 |
| 2.442530704 | 1.185752543 | 0.235720038 | 0.667356402 |
| 0.498186936 | -1.185677048 | 0.235749862 | 0.667394366 |
| 0.637075676 | 1.185412281 | 0.235854478 | 0.667644043 |
| 0.161060225 | -1.185274181 | 0.235909058 | 0.667695954 |
| 0.633363264 | -1.185243318 | 0.235921257 | 0.667695954 |
| 0.239267953 | -1.185209411 | 0.23593466 | 0.667695954 |
| 0.3381172 | 1.185199681 | 0.235938506 | 0.667695954 |
| 0.125174267 | -1.184994575 | 0.236019592 | 0.667805104 |
| 0.061948442 | 1.184979736 | 0.236025459 | 0.667805104 |
| 0.157812916 | 1.184977482 | 0.23602635 | 0.667805104 |
| 0.578427612 | -1.184826832 | 0.236085921 | 0.667927172 |
| 0.375916998 | 1.184329656 | 0.236282594 | 0.668437079 |
| 0.612885031 | -1.184267713 | 0.236307105 | 0.66845991 |
| 2.401095553 | -1.184145558 | 0.236355449 | 0.668519135 |
| 0.362814943 | -1.184131716 | 0.236360927 | 0.668519135 |
| 0.182746331 | 1.184084734 | 0.236379522 | 0.668525224 |
| 0.897233869 | 1.184030048 | 0.236401168 | 0.668539939 |
| 1.567971587 | 1.183798752 | 0.236492736 | 0.668708037 |
| 0.27048955 | -1.183783297 | 0.236498856 | 0.668708037 |
| 0.088154832 | -1.183748875 | 0.236512485 | 0.668708037 |
| 1.044389031 | 1.183713741 | 0.236526398 | 0.668708037 |
| 0.305184415 | 1.183650754 | 0.236551341 | 0.668732054 |
| 0.605328366 | 1.183475635 | 0.236620697 | 0.668815065 |
| 0.497195523 | 1.183468492 | 0.236623527 | 0.668815065 |
| 0.322991044 | -1.183452014 | 0.236630053 | 0.668815065 |
| 0.40566753 | -1.183381212 | 0.2366581 | 0.66884784 |
| 0.392098469 | -1.183279604 | 0.236698353 | 0.668888404 |
| 0.390066095 | -1.183222818 | 0.236720852 | 0.668888404 |
| 0.235733232 | -1.183220407 | 0.236721807 | 0.668888404 |
| 0.923370093 | -1.183071088 | 0.236780975 | 0.669009095 |
| 0.090027468 | 1.1829799 | 0.236817114 | 0.669064708 |
| 0.228900053 | 1.182920774 | 0.236840547 | 0.66908442 |
| 2.473802787 | 1.182811479 | 0.23688387 | 0.669160314 |
| 0.367087078 | 1.182716032 | 0.236921708 | 0.669220704 |
| 1.989203262 | -1.182578761 | 0.236976134 | 0.669327937 |
| 0.959693141 | 1.182356638 | 0.237064221 | 0.66950373 |
| 0.172226632 | 1.182260104 | 0.23710251 | 0.66950373 |
| 0.224634699 | 1.182234032 | 0.237112852 | 0.66950373 |

| | | | |
|---|---|---|---|
| 0.394799035 | -1.182201279 | 0.237125845 | 0.66950373 |
| 2.521097969 | 1.182162113 | 0.237141383 | 0.66950373 |
| 0.132845594 | -1.182126452 | 0.23715553 | 0.66950373 |
| 0.215713847 | -1.182121388 | 0.237157539 | 0.66950373 |
| 1.081734673 | -1.182089709 | 0.237170107 | 0.66950373 |
| 0.0823591 | 1.182040459 | 0.237189648 | 0.669512406 |
| 1.134729771 | 1.181909968 | 0.237241426 | 0.669612073 |
| 0.225834523 | 1.181708615 | 0.237321339 | 0.669791128 |
| 1.018322897 | 1.181528271 | 0.23739293 | 0.669907473 |
| 0.262775041 | 1.181521757 | 0.237395516 | 0.669907473 |
| 0.317292431 | -1.181378101 | 0.237452553 | 0.669979613 |
| 0.653503032 | -1.181374366 | 0.237454037 | 0.669979613 |
| 0.327335603 | 1.181268419 | 0.237496109 | 0.670024004 |
| 1.215850375 | -1.18125175 | 0.237502729 | 0.670024004 |
| 0.147908892 | 1.180929485 | 0.237630737 | 0.670338618 |
| 0.188310515 | 1.180749756 | 0.237702149 | 0.670478255 |
| 0.448499094 | -1.1807219 | 0.237713219 | 0.670478255 |
| 0.224830651 | -1.180622249 | 0.237752821 | 0.670503638 |
| 0.290307345 | -1.180561143 | 0.237777107 | 0.670503638 |
| 0.673073373 | -1.180542534 | 0.237784504 | 0.670503638 |
| 0.47380075 | 1.180533277 | 0.237788183 | 0.670503638 |
| 1.157428282 | -1.180435323 | 0.23782712 | 0.670566924 |
| 0.421615779 | 1.180230472 | 0.237908563 | 0.670637496 |
| 0.198893932 | 1.180224439 | 0.237910961 | 0.670637496 |
| 1.05994725 | 1.180221946 | 0.237911953 | 0.670637496 |
| 0.487782018 | -1.180206416 | 0.237918128 | 0.670637496 |
| 0.317585311 | -1.179985784 | 0.238005869 | 0.67083831 |
| 0.170549954 | 1.179928948 | 0.238028475 | 0.670855522 |
| 1.249524504 | 1.179859825 | 0.238055971 | 0.670886509 |
| 0.350073502 | -1.17966008 | 0.238135437 | 0.671063945 |
| 0.564604165 | 1.179303727 | 0.238277255 | 0.671365775 |
| 1.530360672 | -1.179301058 | 0.238278317 | 0.671365775 |
| 0.122268343 | 1.179266477 | 0.238292083 | 0.671365775 |
| 0.366826795 | -1.179044806 | 0.238380335 | 0.67156788 |
| 1.992132164 | -1.178698644 | 0.238518196 | 0.671891656 |
| 1.237537963 | 1.178669601 | 0.238529765 | 0.671891656 |
| 0.304120851 | -1.178617353 | 0.238550579 | 0.671891656 |
| 0.491400376 | 1.178590279 | 0.238561364 | 0.671891656 |
| 0.212783957 | 1.178519632 | 0.238589511 | 0.671924383 |
| 0.063729936 | -1.178321028 | 0.238668648 | 0.67208669 |
| 2.462052626 | 1.178259461 | 0.238693184 | 0.67208669 |
| 0.236127199 | -1.178203372 | 0.238715539 | 0.67208669 |
| 0.233906311 | -1.17816893 | 0.238729267 | 0.67208669 |
| 1.321260016 | 1.178164192 | 0.238731155 | 0.67208669 |
| 1.118817558 | -1.178065683 | 0.238770422 | 0.67208669 |

| | | | |
| --- | --- | --- | --- |
| 0.284290167 | -1.178058757 | 0.238773183 | 0.67208669 |
| 0.203579022 | 1.178043199 | 0.238779385 | 0.67208669 |
| 0.087933123 | 1.177793306 | 0.238879018 | 0.672298997 |
| 1.11530808 | -1.177771071 | 0.238887885 | 0.672298997 |
| 0.299649538 | 1.177700758 | 0.238915925 | 0.672331372 |
| 1.106786363 | -1.177515707 | 0.238989732 | 0.672450573 |
| 1.097025833 | 1.177511622 | 0.238991362 | 0.672450573 |
| 0.33866207 | -1.177421018 | 0.239027505 | 0.672475379 |
| 0.45594752 | -1.177360668 | 0.239051581 | 0.672475379 |
| 0.142682815 | -1.177318287 | 0.239068491 | 0.672475379 |
| 0.708132117 | -1.177315981 | 0.239069411 | 0.672475379 |
| 0.738318407 | -1.177282231 | 0.239082877 | 0.672475379 |
| 0.203878069 | -1.177104436 | 0.239153825 | 0.672555559 |
| 0.132833081 | -1.177102234 | 0.239154703 | 0.672555559 |
| 0.495164728 | 1.177086437 | 0.239161008 | 0.672555559 |
| 0.09056432 | -1.17697022 | 0.239207393 | 0.672613788 |
| 0.076707423 | -1.176912713 | 0.239230347 | 0.672613788 |
| 0.200804138 | -1.176910216 | 0.239231344 | 0.672613788 |
| 1.547495974 | 1.176829722 | 0.239263477 | 0.672615954 |
| 0.157827935 | 1.176825403 | 0.239265201 | 0.672615954 |
| 0.299400659 | 1.176685653 | 0.239320996 | 0.672726291 |
| 0.407861513 | -1.176526743 | 0.239384452 | 0.672852898 |
| 0.402089815 | 1.176489978 | 0.239399135 | 0.672852898 |
| 0.319284106 | 1.176390134 | 0.239439012 | 0.672901758 |
| 0.675878624 | -1.176363578 | 0.23944962 | 0.672901758 |
| 0.235271104 | -1.176320864 | 0.239466682 | 0.672903196 |
| 1.968070625 | 1.175952047 | 0.239614039 | 0.673270739 |
| 1.207904931 | -1.175843488 | 0.239657425 | 0.673291388 |
| 1.182084136 | 1.175759628 | 0.239690943 | 0.673291388 |
| 0.155784117 | -1.175757416 | 0.239691828 | 0.673291388 |
| 0.627419177 | 1.175735886 | 0.239700434 | 0.673291388 |
| 0.509703732 | -1.175726496 | 0.239704187 | 0.673291388 |
| 0.143779663 | 1.175439721 | 0.23981884 | 0.673558227 |
| 0.291801297 | -1.175406011 | 0.23983232 | 0.673558227 |
| 0.547550748 | 1.175208538 | 0.239911295 | 0.673715867 |
| 0.366215345 | -1.175182798 | 0.239921591 | 0.673715867 |
| 1.507890839 | -1.17498434 | 0.240000981 | 0.673892257 |
| 0.363730789 | 1.174901902 | 0.240033965 | 0.673938328 |
| 0.213808677 | 1.174846303 | 0.240056212 | 0.673954251 |
| 2.46088168 | 1.174657161 | 0.240131905 | 0.674120209 |
| 0.72296728 | -1.174575975 | 0.2401644 | 0.674164883 |
| 0.24628613 | -1.174525941 | 0.240184428 | 0.674174557 |
| 0.541702824 | 1.174263394 | 0.240289541 | 0.67442304 |
| 0.529490218 | 1.174151877 | 0.240334198 | 0.674501816 |
| 0.352738557 | 1.17408132 | 0.240362455 | 0.674534225 |

| | | | |
|---|---|---|---|
| 0.194285567 | 1.174040194 | 0.240378926 | 0.674534225 |
| 0.477126839 | 1.173967487 | 0.240408049 | 0.67453832 |
| 0.377962462 | 1.173953711 | 0.240413567 | 0.67453832 |
| 0.645031276 | 1.173810732 | 0.240470844 | 0.67465247 |
| 1.441180017 | -1.173585562 | 0.240561067 | 0.674859026 |
| 0.268796655 | 1.173412736 | 0.240630332 | 0.674932038 |
| 0.17292279 | -1.173395086 | 0.240637407 | 0.674932038 |
| 0.49816488 | -1.173384694 | 0.240641572 | 0.674932038 |
| 0.591571274 | -1.173354953 | 0.240653494 | 0.674932038 |
| 0.390274761 | 1.173274182 | 0.240685872 | 0.674976286 |
| 0.112262495 | -1.173214717 | 0.240709712 | 0.674996583 |
| 0.288098389 | -1.173169833 | 0.240727707 | 0.67500049 |
| 0.187733488 | -1.172958996 | 0.240812249 | 0.675158096 |
| 1.035339379 | -1.172945911 | 0.240817497 | 0.675158096 |
| 0.454417366 | -1.17290543 | 0.240833732 | 0.675158096 |
| 0.314876191 | -1.172728765 | 0.240904592 | 0.675310184 |
| 0.521003508 | -1.172558709 | 0.240972816 | 0.675425818 |
| 0.217247813 | -1.172543129 | 0.240979067 | 0.675425818 |
| 1.896741257 | 1.17238694 | 0.241041741 | 0.675554911 |
| 0.578948406 | -1.17232386 | 0.241067056 | 0.67556575 |
| 2.469127109 | 1.172294499 | 0.24107884 | 0.67556575 |
| 0.487272295 | -1.172203936 | 0.241115189 | 0.675601526 |
| 3.228613174 | 1.172179892 | 0.24112484 | 0.675601526 |
| 0.653771035 | -1.172085468 | 0.241162744 | 0.675661165 |
| 0.275122846 | -1.171854808 | 0.241255354 | 0.675874055 |
| 1.905045566 | 1.171762023 | 0.241292614 | 0.675931865 |
| 0.324378067 | -1.171673936 | 0.241327991 | 0.675984393 |
| 0.18157517 | -1.171379222 | 0.24144638 | 0.676269422 |
| 0.313036756 | 1.17093512 | 0.241624857 | 0.6767227 |
| 0.177652113 | -1.170811583 | 0.241674521 | 0.676815173 |
| 0.599462779 | 1.170702485 | 0.241718386 | 0.676891393 |
| 1.157192203 | -1.170595676 | 0.241761336 | 0.676965041 |
| 1.182920884 | 1.170429888 | 0.241828014 | 0.677100263 |
| 0.129963796 | 1.170373558 | 0.241850672 | 0.677100263 |
| 0.263868578 | -1.170276964 | 0.241889529 | 0.677100263 |
| 0.423971388 | 1.170207738 | 0.24191738 | 0.677100263 |
| 0.388249906 | -1.170205226 | 0.24191839 | 0.677100263 |
| 1.527378027 | 1.17020042 | 0.241920324 | 0.677100263 |
| 0.470831502 | 1.170151782 | 0.241939893 | 0.677100263 |
| 0.438205351 | 1.17014442 | 0.241942855 | 0.677100263 |
| 0.230947469 | 1.170004522 | 0.241999149 | 0.677184293 |
| 1.127246642 | -1.16997642 | 0.242010458 | 0.677184293 |
| 0.215142782 | 1.169945634 | 0.242022848 | 0.677184293 |
| 0.42365716 | -1.169822416 | 0.242072441 | 0.677276445 |
| 0.307636363 | 1.16960053 | 0.242161764 | 0.677452752 |

| | | | |
|---|---|---|---|
| 0.082545768 | -1.169583102 | 0.242168781 | 0.677452752 |
| 0.388036822 | -1.169509299 | 0.242198497 | 0.677489266 |
| 0.204013922 | 1.169427136 | 0.242231582 | 0.677534608 |
| 0.323423902 | 1.16938628 | 0.242248035 | 0.677534608 |
| 0.63119049 | 1.169058059 | 0.24238024 | 0.677832591 |
| 0.229410028 | 1.169038998 | 0.24238792 | 0.677832591 |
| 0.126646763 | 1.168929728 | 0.242431945 | 0.677864538 |
| 0.088642736 | -1.168927883 | 0.242432688 | 0.677864538 |
| 0.266728658 | -1.168875697 | 0.242453717 | 0.677876716 |
| 3.147428152 | -1.168681846 | 0.242531839 | 0.677968515 |
| 0.178958001 | -1.168677457 | 0.242533608 | 0.677968515 |
| 0.677867972 | 1.168653601 | 0.242543223 | 0.677968515 |
| 0.394590093 | -1.168619557 | 0.242556945 | 0.677968515 |
| 0.921642859 | -1.168587357 | 0.242569924 | 0.677968515 |
| 0.682391036 | -1.168411495 | 0.24264082 | 0.678120049 |
| 1.672480798 | -1.168314091 | 0.242680094 | 0.678183191 |
| 0.19810458 | 1.16816433 | 0.242740485 | 0.678305337 |
| 0.128412541 | -1.167998821 | 0.24280724 | 0.678445247 |
| 0.208225825 | 1.167937319 | 0.242832049 | 0.67846794 |
| 0.431408774 | 1.167779531 | 0.242895707 | 0.678590677 |
| 0.174704986 | -1.167745695 | 0.242909359 | 0.678590677 |
| 0.23343806 | 1.167686645 | 0.242933186 | 0.678610612 |
| 0.223577908 | 1.16758178 | 0.242975503 | 0.678682194 |
| 0.26897626 | -1.167517205 | 0.243001564 | 0.67870836 |
| 3.142184554 | -1.167464243 | 0.24302294 | 0.678721439 |
| 1.522805848 | -1.167334353 | 0.243075371 | 0.678751028 |
| 0.604757634 | -1.167249786 | 0.243109511 | 0.678751028 |
| 1.194282628 | 1.167228899 | 0.243117943 | 0.678751028 |
| 0.180463919 | 1.167201259 | 0.243129103 | 0.678751028 |
| 0.161858111 | 1.167179339 | 0.243137953 | 0.678751028 |
| 0.41576778 | 1.167121016 | 0.243161502 | 0.678751028 |
| 0.435427507 | 1.167118931 | 0.243162344 | 0.678751028 |
| 0.577492905 | 1.167107181 | 0.243167088 | 0.678751028 |
| 2.572406805 | 1.167008519 | 0.243206929 | 0.678798364 |
| 0.10260161 | 1.166982499 | 0.243217437 | 0.678798364 |
| 0.788330578 | -1.166878107 | 0.243259598 | 0.678869432 |
| 1.0882989 | -1.166784992 | 0.243297209 | 0.678923121 |
| 0.20910198 | 1.166738523 | 0.243315981 | 0.678923121 |
| 1.804862777 | 1.166683096 | 0.243338372 | 0.678923121 |
| 0.118059433 | 1.166643182 | 0.243354497 | 0.678923121 |
| 0.15944024 | -1.166608361 | 0.243368565 | 0.678923121 |
| 0.613044971 | 1.166563857 | 0.243386546 | 0.678923121 |
| 0.138404827 | 1.166541139 | 0.243395726 | 0.678923121 |
| 1.573923842 | 1.16635359 | 0.243471514 | 0.679087935 |
| 0.158452522 | -1.166168021 | 0.243546519 | 0.679146603 |

| | | | |
|---|---|---|---|
| 0.082826808 | 1.166146127 | 0.24355537 | 0.679146603 |
| 2.522412994 | 1.166062819 | 0.243589048 | 0.679146603 |
| 0.379564934 | -1.166010486 | 0.243610206 | 0.679146603 |
| 0.105296999 | -1.165994313 | 0.243616745 | 0.679146603 |
| 0.226873953 | 1.165988589 | 0.243619059 | 0.679146603 |
| 0.37594019 | 1.165976718 | 0.243623859 | 0.679146603 |
| 1.925319555 | -1.165970979 | 0.243626179 | 0.679146603 |
| 0.444632699 | 1.165868397 | 0.243667658 | 0.679215662 |
| 0.128014509 | -1.165781649 | 0.243702739 | 0.679266878 |
| 0.391256822 | 1.165463326 | 0.243831497 | 0.679423442 |
| 0.391256822 | 1.165463326 | 0.243831497 | 0.679423442 |
| 0.391256822 | 1.165463326 | 0.243831497 | 0.679423442 |
| 0.110931197 | 1.165446456 | 0.243838322 | 0.679423442 |
| 1.495900571 | -1.16543622 | 0.243842463 | 0.679423442 |
| 0.567511503 | -1.16533609 | 0.243882976 | 0.679489758 |
| 0.195914475 | -1.165257391 | 0.243914821 | 0.679531917 |
| 0.086187331 | 1.164874766 | 0.244069689 | 0.679899056 |
| 0.186869945 | 1.164849177 | 0.244080049 | 0.679899056 |
| 0.11545221 | -1.164800174 | 0.244099888 | 0.679907738 |
| 1.464308831 | 1.164751565 | 0.24411957 | 0.679915979 |
| 0.467127869 | 1.164196094 | 0.244344553 | 0.680486992 |
| 0.30305857 | -1.16411499 | 0.244377415 | 0.680486992 |
| 0.417595135 | -1.164105457 | 0.244381278 | 0.680486992 |
| 0.215627092 | 1.164080142 | 0.244391536 | 0.680486992 |
| 1.987382934 | 1.16401517 | 0.244417864 | 0.680513697 |
| 0.899519266 | 1.163919345 | 0.244456699 | 0.680570162 |
| 0.554185795 | -1.163866456 | 0.244478135 | 0.680570162 |
| 0.22948054 | 1.163841227 | 0.244488361 | 0.680570162 |
| 1.030298367 | 1.163325885 | 0.244697307 | 0.681105163 |
| 2.455249943 | 1.1632577 | 0.244724963 | 0.681116428 |
| 1.634975351 | 1.163233301 | 0.244734859 | 0.681116428 |
| 0.366646039 | -1.16313906 | 0.244773087 | 0.681172066 |
| 0.993977065 | 1.163071981 | 0.244800299 | 0.681172066 |
| 0.091321295 | -1.162968603 | 0.244842241 | 0.681172066 |
| 0.356205552 | -1.162957865 | 0.244846598 | 0.681172066 |
| 0.374353512 | 1.162911326 | 0.244865482 | 0.681172066 |
| 1.226705909 | -1.162909899 | 0.244866061 | 0.681172066 |
| 0.066165913 | 1.162894951 | 0.244872126 | 0.681172066 |
| 3.198962808 | -1.162823804 | 0.244900997 | 0.681183301 |
| 0.522392439 | -1.162802425 | 0.244909673 | 0.681183301 |
| 0.330393529 | -1.162749671 | 0.244931082 | 0.681196248 |
| 2.520652319 | -1.162472783 | 0.245043474 | 0.681462214 |
| 1.037423449 | -1.162414505 | 0.245067134 | 0.681481399 |
| 0.276656099 | 1.162323386 | 0.245104131 | 0.681496419 |
| 1.011913888 | 1.162318637 | 0.245106059 | 0.681496419 |

| | | | |
|---|---|---|---|
| 0.287658676 | -1.162204704 | 0.245152324 | 0.681578446 |
| 0.482099313 | -1.162061086 | 0.245210653 | 0.681676128 |
| 0.613634734 | -1.162035634 | 0.245220991 | 0.681676128 |
| 0.168798527 | -1.161878046 | 0.245285006 | 0.681770911 |
| 1.436524735 | 1.161849155 | 0.245296743 | 0.681770911 |
| 0.091035656 | 1.16178811 | 0.245321545 | 0.681770911 |
| 0.989321244 | -1.161619575 | 0.245390027 | 0.681770911 |
| 0.442351985 | -1.161617692 | 0.245390792 | 0.681770911 |
| 0.064648964 | 1.161572493 | 0.245409161 | 0.681770911 |
| 1.530250855 | -1.161463435 | 0.245453485 | 0.681770911 |
| 0.164963052 | -1.161283818 | 0.245526498 | 0.681770911 |
| 0.15988812 | 1.161261278 | 0.245535662 | 0.681770911 |
| 0.209558489 | -1.161200629 | 0.245560319 | 0.681770911 |
| 2.526177457 | 1.161179362 | 0.245568966 | 0.681770911 |
| 0.300187926 | -1.161171657 | 0.245572099 | 0.681770911 |
| 0.619275615 | -1.161155477 | 0.245578677 | 0.681770911 |
| 0.603318539 | 1.16113143 | 0.245588455 | 0.681770911 |
| 0.248949087 | -1.161108161 | 0.245597916 | 0.681770911 |
| 3.190175846 | -1.161093696 | 0.245603798 | 0.681770911 |
| 0.577592832 | -1.1610706 | 0.24561319 | 0.681770911 |
| 0.106987921 | 1.161059141 | 0.245617849 | 0.681770911 |
| 1.109577097 | 1.161044033 | 0.245623993 | 0.681770911 |
| 1.109577097 | 1.161044033 | 0.245623993 | 0.681770911 |
| 1.109577097 | 1.161044033 | 0.245623993 | 0.681770911 |
| 1.109577097 | 1.161044033 | 0.245623993 | 0.681770911 |
| 0.475365642 | 1.160997105 | 0.245643077 | 0.681777338 |
| 0.367497009 | -1.16083911 | 0.245707335 | 0.681909134 |
| 0.361700809 | -1.160741189 | 0.245747166 | 0.681968054 |
| 0.103836048 | 1.16070445 | 0.245762112 | 0.681968054 |
| 0.130127409 | 1.160620958 | 0.245796079 | 0.682015762 |
| 2.031284312 | -1.160389222 | 0.245890373 | 0.682230844 |
| 0.621060135 | -1.16020969 | 0.245963443 | 0.682387011 |
| 0.721270075 | 1.159788631 | 0.246134874 | 0.682785246 |
| 0.319303954 | 1.159774641 | 0.246140571 | 0.682785246 |
| 0.122207359 | -1.159712253 | 0.24616598 | 0.682809143 |
| 0.131930291 | -1.159652024 | 0.246190511 | 0.682809384 |
| 0.11438473 | 1.159629573 | 0.246199655 | 0.682809384 |
| 0.207241309 | 1.15958133 | 0.246219306 | 0.682817308 |
| 0.608371204 | 1.159539016 | 0.246236542 | 0.682818534 |
| 0.123869537 | 1.159484152 | 0.246258893 | 0.68283394 |
| 1.052797436 | -1.159399671 | 0.246293311 | 0.682882803 |
| 0.462634436 | 1.159312095 | 0.246328993 | 0.682902925 |
| 0.999461265 | 1.159299414 | 0.24633416 | 0.682902925 |
| 0.432809115 | 1.15920323 | 0.246373355 | 0.682936171 |
| 0.360410453 | -1.15910148 | 0.246414823 | 0.682936171 |

| | | | |
|---|---|---|---|
| 0.076910198 | 1.159078946 | 0.246424007 | 0.682936171 |
| 0.133917234 | -1.159067442 | 0.246428696 | 0.682936171 |
| 1.561429238 | -1.159063902 | 0.246430139 | 0.682936171 |
| 0.17534038 | -1.15890388 | 0.246495367 | 0.682998877 |
| 0.069310059 | -1.158899264 | 0.246497249 | 0.682998877 |
| 1.170508976 | -1.158813377 | 0.246532263 | 0.682998877 |
| 0.271421201 | -1.158779818 | 0.246545946 | 0.682998877 |
| 0.205714094 | -1.158715876 | 0.246572018 | 0.682998877 |
| 0.255566413 | 1.158699257 | 0.246578794 | 0.682998877 |
| 1.412238806 | 1.158692437 | 0.246581575 | 0.682998877 |
| 2.518164364 | 1.158678754 | 0.246587154 | 0.682998877 |
| 0.488766373 | 1.158607464 | 0.246616225 | 0.683032866 |
| 2.472265624 | -1.158503275 | 0.246658716 | 0.683076638 |
| 0.426139613 | 1.158475645 | 0.246669985 | 0.683076638 |
| 2.15021345 | 1.158445131 | 0.246682431 | 0.683076638 |
| 0.362258947 | -1.158385032 | 0.246706944 | 0.683097994 |
| 0.263580043 | 1.158307852 | 0.246738428 | 0.683138645 |
| 0.381342971 | 1.158234729 | 0.246768259 | 0.683174717 |
| 1.065894792 | -1.158102176 | 0.246822342 | 0.683269436 |
| 1.094714279 | -1.158068501 | 0.246836083 | 0.683269436 |
| 0.172944419 | -1.157973631 | 0.246874797 | 0.683330077 |
| 0.315205966 | 1.157689251 | 0.246990872 | 0.683526044 |
| 0.381401485 | 1.157641169 | 0.247010501 | 0.683526044 |
| 0.543406559 | 1.157635464 | 0.24701283 | 0.683526044 |
| 0.113136126 | 1.157633241 | 0.247013738 | 0.683526044 |
| 1.425144254 | -1.157594256 | 0.247029654 | 0.683526044 |
| 1.949067833 | 1.157353991 | 0.247127763 | 0.683650391 |
| 0.134534817 | 1.157262036 | 0.247165319 | 0.683650391 |
| 0.163942509 | -1.15721161 | 0.247185915 | 0.683650391 |
| 1.48035165 | 1.157162195 | 0.2472061 | 0.683650391 |
| 1.269430723 | -1.157161101 | 0.247206547 | 0.683650391 |
| 0.195024604 | 1.157138679 | 0.247215706 | 0.683650391 |
| 0.214981011 | -1.157081886 | 0.247238907 | 0.683650391 |
| 3.156398053 | -1.157072035 | 0.247242931 | 0.683650391 |
| 0.283896555 | 1.157046395 | 0.247253406 | 0.683650391 |
| 0.278147382 | 1.157017381 | 0.247265259 | 0.683650391 |
| 0.064595762 | -1.157009616 | 0.247268432 | 0.683650391 |
| 0.352939867 | 1.156990186 | 0.24727637 | 0.683650391 |
| 0.229509741 | 1.156944602 | 0.247294994 | 0.683655394 |
| 0.118254942 | -1.156782501 | 0.247361233 | 0.683792019 |
| 0.321712435 | 1.15668922 | 0.247399356 | 0.683850908 |
| 0.133998961 | -1.156597219 | 0.247436959 | 0.683908354 |
| 0.81804197 | -1.156488378 | 0.24748145 | 0.683984829 |
| 0.346993668 | -1.156358879 | 0.247534394 | 0.684084652 |
| 0.343819575 | -1.156228174 | 0.247587839 | 0.684146329 |

| | | | |
|---|---|---|---|
| 0.233168234 | -1.156186371 | 0.247604933 | 0.684146329 |
| 0.33360201 | -1.156180846 | 0.247607193 | 0.684146329 |
| 0.163989093 | -1.15612262 | 0.247631005 | 0.684165629 |
| 0.099328995 | 1.156053919 | 0.247659103 | 0.684196766 |
| 0.204973085 | 1.155873734 | 0.247732808 | 0.684353886 |
| 0.222703991 | -1.15580694 | 0.247760134 | 0.684382873 |
| 0.149293113 | 1.155445495 | 0.247908041 | 0.684744913 |
| 1.535581443 | 1.155394053 | 0.247929096 | 0.684756552 |
| 0.384015553 | -1.155295508 | 0.247969435 | 0.684821443 |
| 0.236856666 | -1.155195812 | 0.248010249 | 0.684873348 |
| 0.572596794 | 1.155076562 | 0.248059075 | 0.684873348 |
| 0.087632093 | -1.15503885 | 0.248074518 | 0.684873348 |
| 0.351680333 | -1.155038198 | 0.248074784 | 0.684873348 |
| 0.283379384 | -1.155023325 | 0.248080875 | 0.684873348 |
| 1.502676375 | 1.155002757 | 0.248089298 | 0.684873348 |
| 0.675325915 | -1.154876855 | 0.248140859 | 0.684969178 |
| 0.44289001 | -1.154778084 | 0.248181314 | 0.685034343 |
| 0.423502068 | -1.154653006 | 0.248232551 | 0.685045682 |
| 1.029358765 | -1.154601877 | 0.248253498 | 0.685045682 |
| 0.400805215 | 1.154568516 | 0.248267166 | 0.685045682 |
| 0.307073037 | -1.154535107 | 0.248280854 | 0.685045682 |
| 0.106277503 | 1.15452674 | 0.248284282 | 0.685045682 |
| 1.072544032 | 1.154459476 | 0.248311843 | 0.685045682 |
| 1.973580902 | -1.154443908 | 0.248318222 | 0.685045682 |
| 1.651187833 | -1.154386453 | 0.248341767 | 0.685045682 |
| 0.292366439 | 1.154316953 | 0.248370249 | 0.685045682 |
| 0.117467626 | 1.154302084 | 0.248376342 | 0.685045682 |
| 0.556936344 | 1.154256384 | 0.248395072 | 0.685045682 |
| 0.393206781 | -1.154236613 | 0.248403176 | 0.685045682 |
| 0.389666514 | 1.154232547 | 0.248404842 | 0.685045682 |
| 0.945624442 | -1.154192376 | 0.248421308 | 0.685045682 |
| 0.31227734 | 1.154150872 | 0.24843832 | 0.685046131 |
| 0.697522242 | 1.153993543 | 0.248502816 | 0.685177506 |
| 0.140956267 | -1.153934581 | 0.24852699 | 0.685197693 |
| 0.163320229 | -1.153846663 | 0.248563039 | 0.685244718 |
| 0.418966258 | 1.153810777 | 0.248577755 | 0.685244718 |
| 0.451979621 | -1.153609665 | 0.248660234 | 0.685401877 |
| 1.488233428 | -1.153468345 | 0.248718203 | 0.685401877 |
| 0.275131186 | -1.153463619 | 0.248720142 | 0.685401877 |
| 0.157932492 | -1.153280935 | 0.248795093 | 0.685401877 |
| 0.54296442 | -1.153237885 | 0.248812757 | 0.685401877 |
| 0.222542807 | -1.153177814 | 0.248837408 | 0.685401877 |
| 0.175447431 | 1.153164559 | 0.248842847 | 0.685401877 |
| 0.272522137 | 1.153147967 | 0.248849656 | 0.685401877 |
| 0.559789512 | -1.153140963 | 0.24885253 | 0.685401877 |

| | | | |
|---|---|---|---|
| 1.504023075 | 1.153121722 | 0.248860427 | 0.685401877 |
| 1.957292526 | -1.153115113 | 0.248863139 | 0.685401877 |
| 0.527549095 | 1.153096798 | 0.248870656 | 0.685401877 |
| 1.443840313 | -1.153071348 | 0.248881101 | 0.685401877 |
| 0.393398057 | -1.153067895 | 0.248882518 | 0.685401877 |
| 0.097938479 | 1.153000969 | 0.248909987 | 0.685401877 |
| 0.914484573 | -1.152956045 | 0.248928426 | 0.685401877 |
| 0.924721055 | 1.15294791 | 0.248931766 | 0.685401877 |
| 1.551144363 | -1.152905013 | 0.248949374 | 0.685401877 |
| 0.112884887 | 1.152891157 | 0.248955062 | 0.685401877 |
| 0.101927578 | -1.152651935 | 0.249053277 | 0.685625848 |
| 0.230944094 | -1.152588428 | 0.249079355 | 0.685651214 |
| 0.401952413 | -1.1524675 | 0.249129017 | 0.685741493 |
| 1.098501788 | -1.152286334 | 0.249203431 | 0.685861507 |
| 0.195622283 | -1.152279212 | 0.249206357 | 0.685861507 |
| 0.145070584 | 1.152088058 | 0.24928489 | 0.685889189 |
| 0.674988156 | -1.152025118 | 0.249310752 | 0.685889189 |
| 2.518173689 | -1.152013227 | 0.249315638 | 0.685889189 |
| 0.315634631 | 1.152001204 | 0.249320579 | 0.685889189 |
| 0.093909542 | -1.151997618 | 0.249322052 | 0.685889189 |
| 0.492528739 | -1.151971179 | 0.249332917 | 0.685889189 |
| 0.183711844 | 1.15196732 | 0.249334503 | 0.685889189 |
| 0.651020735 | -1.151914727 | 0.249356116 | 0.685902237 |
| 0.244492361 | -1.151861113 | 0.24937815 | 0.685916441 |
| 0.134515354 | -1.151807208 | 0.249400305 | 0.685930975 |
| 0.259157018 | -1.151741906 | 0.249427147 | 0.685934674 |
| 0.637651046 | 1.151704062 | 0.249442702 | 0.685934674 |
| 0.338230715 | -1.151624814 | 0.24947528 | 0.685934674 |
| 0.273966508 | -1.151615304 | 0.24947919 | 0.685934674 |
| 0.700386031 | -1.151598729 | 0.249486004 | 0.685934674 |
| 0.344335718 | 1.151499324 | 0.249526873 | 0.68600065 |
| 0.288319947 | -1.151424938 | 0.249557459 | 0.686038349 |
| 0.172228006 | -1.151158224 | 0.249667148 | 0.686282338 |
| 0.13640589 | -1.151127045 | 0.249679973 | 0.686282338 |
| 0.109341816 | -1.151041015 | 0.249715362 | 0.686333212 |
| 0.693735509 | 1.15099531 | 0.249734165 | 0.686338494 |
| 0.178971228 | -1.150764789 | 0.249829014 | 0.686547625 |
| 0.514426287 | -1.150726749 | 0.249844668 | 0.686547625 |
| 0.148186539 | -1.150687263 | 0.249860918 | 0.686547625 |
| 0.152378108 | -1.150576763 | 0.249906397 | 0.686584891 |
| 0.238851916 | -1.150572251 | 0.249908254 | 0.686584891 |
| 0.105358717 | 1.150470872 | 0.249949984 | 0.68665314 |
| 0.09901932 | 1.15038819 | 0.249984022 | 0.686696507 |
| 0.613031134 | -1.150350474 | 0.24999955 | 0.686696507 |
| 1.014482075 | -1.150281931 | 0.250027771 | 0.686727629 |

| | | | |
|---|---|---|---|
| 0.405942732 | 1.150238639 | 0.250045596 | 0.686730197 |
| 1.053970201 | -1.150056644 | 0.250120542 | 0.686889631 |
| 0.118195836 | -1.149989392 | 0.25014824 | 0.6869193 |
| 0.749559854 | -1.149928761 | 0.250173214 | 0.686941482 |
| 0.631078982 | -1.149606118 | 0.250306137 | 0.687245624 |
| 0.199034371 | -1.149577855 | 0.250317783 | 0.687245624 |
| 0.16324163 | -1.149528995 | 0.250337918 | 0.687254495 |
| 0.455622755 | 1.149361327 | 0.25040702 | 0.687397786 |
| 0.21707507 | -1.14924471 | 0.25045509 | 0.687448472 |
| 0.458721312 | -1.149234496 | 0.2504593 | 0.687448472 |
| 0.149470619 | -1.149038857 | 0.250539959 | 0.68762344 |
| 0.268294648 | 1.148942624 | 0.25057964 | 0.687666046 |
| 1.668906238 | 1.148888816 | 0.25060183 | 0.687666046 |
| 0.419677983 | 1.148878164 | 0.250606223 | 0.687666046 |
| 0.250718521 | -1.148787235 | 0.250643724 | 0.687722536 |
| 0.755618577 | 1.14872189 | 0.250670676 | 0.687750075 |
| 0.441927177 | -1.148635645 | 0.250706253 | 0.68780127 |
| 0.286692165 | 1.148580352 | 0.250729063 | 0.687817437 |
| 0.340895428 | 1.148379407 | 0.250811971 | 0.687998456 |
| 1.62715955 | 1.148182452 | 0.250893252 | 0.688174987 |
| 2.497647341 | 1.148081164 | 0.250935059 | 0.688185155 |
| 1.580320264 | -1.1480087 | 0.250964972 | 0.688185155 |
| 0.362355156 | -1.147996228 | 0.250970121 | 0.688185155 |
| 0.435598117 | -1.147925595 | 0.250999281 | 0.688185155 |
| 1.359726129 | 1.14790957 | 0.251005897 | 0.688185155 |
| 0.167088551 | 1.147847204 | 0.251031647 | 0.688185155 |
| 2.467160065 | 1.147845098 | 0.251032516 | 0.688185155 |
| 0.107013514 | 1.147810975 | 0.251046605 | 0.688185155 |
| 0.60217317 | 1.147804463 | 0.251049294 | 0.688185155 |
| 0.248752164 | -1.147573623 | 0.251144624 | 0.688339732 |
| 2.524485984 | -1.147572284 | 0.251145177 | 0.688339732 |
| 0.170750638 | -1.147544932 | 0.251156474 | 0.688339732 |
| 0.141643082 | -1.147473927 | 0.251185803 | 0.688373711 |
| 1.508311638 | 1.147264099 | 0.251272487 | 0.688564856 |
| 0.075794386 | 1.14718226 | 0.251306302 | 0.688611107 |
| 0.106343228 | -1.147104827 | 0.251338299 | 0.688625412 |
| 1.075395529 | 1.147083976 | 0.251346916 | 0.688625412 |
| 0.144827838 | -1.147016987 | 0.2513746 | 0.688625412 |
| 0.15395782 | 1.146974348 | 0.251392223 | 0.688625412 |
| 0.349825127 | 1.14695028 | 0.251402171 | 0.688625412 |
| 2.488619967 | -1.146884847 | 0.251429216 | 0.688625412 |
| 0.151527295 | -1.146882754 | 0.251430081 | 0.688625412 |
| 0.130860038 | -1.14682972 | 0.251452003 | 0.688639065 |
| 0.246136865 | 1.146421337 | 0.251620858 | 0.689055085 |
| 0.199997665 | -1.146333433 | 0.251657215 | 0.689068833 |

| | | | |
|---|---|---|---|
| 0.158002299 | -1.146327245 | 0.251659774 | 0.689068833 |
| 0.200039558 | 1.146242074 | 0.251695003 | 0.689118885 |
| 1.554005999 | -1.145949527 | 0.251816037 | 0.689376606 |
| 1.976991343 | 1.145932592 | 0.251823045 | 0.689376606 |
| 0.178097964 | 1.145840505 | 0.251861152 | 0.689434506 |
| 2.537843649 | -1.145729266 | 0.25190719 | 0.689514107 |
| 0.707569028 | 1.145414123 | 0.252037651 | 0.68982476 |
| 2.010842037 | -1.145297134 | 0.252086093 | 0.68987981 |
| 2.026847137 | 1.145260282 | 0.252101354 | 0.68987981 |
| 0.562519697 | -1.14524262 | 0.252108668 | 0.68987981 |
| 0.772892476 | 1.145187332 | 0.252131565 | 0.689896034 |
| 0.363951278 | -1.145023993 | 0.252199219 | 0.690016967 |
| 1.146026854 | 1.144902787 | 0.252249429 | 0.690016967 |
| 0.529014131 | -1.144897552 | 0.252251598 | 0.690016967 |
| 0.35124847 | -1.144874627 | 0.252261096 | 0.690016967 |
| 0.522693791 | 1.144839728 | 0.252275555 | 0.690016967 |
| 0.981627844 | -1.144827257 | 0.252280722 | 0.690016967 |
| 0.284734684 | -1.144793858 | 0.25229456 | 0.690016967 |
| 0.219643974 | 1.144717673 | 0.252326128 | 0.690056885 |
| 0.328124042 | 1.144612666 | 0.252369643 | 0.690129469 |
| 0.335801215 | -1.144303429 | 0.252497822 | 0.690384953 |
| 0.294480525 | 1.144265242 | 0.252513653 | 0.690384953 |
| 0.654103767 | 1.144264381 | 0.25251401 | 0.690384953 |
| 0.258724216 | -1.144219014 | 0.25253282 | 0.690389953 |
| 0.29439606 | 1.14417157 | 0.252552491 | 0.690391356 |
| 0.80457084 | -1.144095382 | 0.252584083 | 0.690391356 |
| 2.07944001 | -1.14409492 | 0.252584274 | 0.690391356 |
| 1.422905739 | 1.14397898 | 0.252632354 | 0.690476355 |
| 0.215246805 | -1.143920649 | 0.252656547 | 0.69049606 |
| 0.592870834 | -1.143879126 | 0.252673769 | 0.690496713 |
| 0.964088847 | -1.14382213 | 0.25269741 | 0.690514907 |
| 1.135010844 | -1.143776581 | 0.252716304 | 0.690520128 |
| 0.396773833 | -1.14370379 | 0.252746501 | 0.690523751 |
| 0.2774715 | -1.143691504 | 0.252751598 | 0.690523751 |
| 1.212320251 | -1.14359074 | 0.252793404 | 0.690539877 |
| 0.407377897 | -1.143532931 | 0.25281739 | 0.690539877 |
| 0.776546506 | -1.143515869 | 0.25282447 | 0.690539877 |
| 1.58687971 | 1.143513539 | 0.252825437 | 0.690539877 |
| 0.136981067 | -1.143421529 | 0.252863618 | 0.69055021 |
| 0.154958593 | 1.143405938 | 0.252870088 | 0.69055021 |
| 0.683247323 | 1.143353988 | 0.252891648 | 0.69055021 |
| 0.515055338 | -1.143290086 | 0.25291817 | 0.69055021 |
| 1.041026135 | 1.143284714 | 0.2529204 | 0.69055021 |
| 1.493579696 | 1.14325827 | 0.252931375 | 0.69055021 |
| 0.300949094 | -1.143217952 | 0.25294811 | 0.69055021 |

| | | | |
| --- | --- | --- | --- |
| 0.497740732 | 1.142919959 | 0.253071825 | 0.690841565 |
| 0.327491506 | -1.142725849 | 0.253152434 | 0.690987567 |
| 0.207910597 | -1.142679305 | 0.253171765 | 0.690987567 |
| 1.000778908 | 1.142650824 | 0.253183595 | 0.690987567 |
| 0.189802677 | 1.142627483 | 0.25319329 | 0.690987567 |
| 0.129209161 | 1.142516452 | 0.253239412 | 0.691048609 |
| 0.491689007 | -1.142491806 | 0.25324965 | 0.691048609 |
| 1.512846895 | -1.142350178 | 0.253308492 | 0.691095228 |
| 0.296266064 | 1.142307722 | 0.253326133 | 0.691095228 |
| 0.640125409 | -1.142182797 | 0.253378045 | 0.691095228 |
| 0.365220139 | 1.142180796 | 0.253378877 | 0.691095228 |
| 0.229776615 | 1.142173685 | 0.253381832 | 0.691095228 |
| 0.312136768 | 1.142146494 | 0.253393132 | 0.691095228 |
| 0.116523893 | 1.1421265 | 0.253401442 | 0.691095228 |
| 1.572280832 | -1.142123432 | 0.253402717 | 0.691095228 |
| 1.930851471 | -1.141831642 | 0.253524007 | 0.69136066 |
| 0.212402245 | 1.141807483 | 0.253534051 | 0.69136066 |
| 1.089587158 | -1.141680587 | 0.253586813 | 0.691458161 |
| 1.483075338 | 1.141414028 | 0.25369767 | 0.691699236 |
| 0.13592782 | -1.141386187 | 0.25370925 | 0.691699236 |
| 1.063626658 | -1.141054038 | 0.253847436 | 0.692029574 |
| 0.49481394 | 1.140923724 | 0.253901666 | 0.692086527 |
| 0.493291181 | 1.14088587 | 0.25391742 | 0.692086527 |
| 0.30220093 | -1.140867197 | 0.253925192 | 0.692086527 |
| 0.185387021 | -1.140840229 | 0.253936416 | 0.692086527 |
| 0.38050054 | -1.140730625 | 0.253982038 | 0.692146996 |
| 0.486605989 | -1.140664558 | 0.254009541 | 0.692146996 |
| 0.161603175 | -1.140656138 | 0.254013046 | 0.692146996 |
| 0.277592794 | 1.140623346 | 0.254026698 | 0.692146996 |
| 0.084967359 | -1.140475712 | 0.254088166 | 0.692268085 |
| 0.272268942 | -1.140358438 | 0.254137001 | 0.692332375 |
| 0.619383851 | 1.140292045 | 0.254164651 | 0.692332375 |
| 0.496310618 | -1.140270622 | 0.254173573 | 0.692332375 |
| 1.143290736 | -1.140255491 | 0.254179875 | 0.692332375 |
| 1.067033304 | 1.140145228 | 0.254225802 | 0.692405388 |
| 0.162921702 | -1.140068484 | 0.254257771 | 0.692405388 |
| 0.162921702 | -1.140068484 | 0.254257771 | 0.692405388 |
| 2.481502713 | 1.139962482 | 0.254301932 | 0.692438156 |
| 0.139117386 | -1.139955511 | 0.254304837 | 0.692438156 |
| 1.263116085 | -1.139904999 | 0.254325882 | 0.692438156 |
| 0.219500739 | 1.139876092 | 0.254337927 | 0.692438156 |
| 0.441319591 | 1.139763259 | 0.254384944 | 0.69251979 |
| 0.29362204 | 1.13969021 | 0.254415387 | 0.692556295 |
| 0.287587866 | 1.139598284 | 0.2544537 | 0.692577579 |
| 0.20959255 | -1.139589709 | 0.254457275 | 0.692577579 |

| | | | |
|---|---|---|---|
| 0.338010036 | -1.139536919 | 0.254479279 | 0.692591105 |
| 0.334054452 | -1.139428891 | 0.254524311 | 0.6926673 |
| 0.091635981 | 1.139373978 | 0.254547205 | 0.692683237 |
| 0.227749387 | 1.139273149 | 0.254589244 | 0.692751271 |
| 0.145596882 | 1.139105747 | 0.254659051 | 0.692877341 |
| 0.1331368 | -1.139080311 | 0.254669659 | 0.692877341 |
| 0.352401088 | -1.138878778 | 0.254753718 | 0.693004397 |
| 0.218702714 | -1.13885275 | 0.254764576 | 0.693004397 |
| 0.251637443 | 1.138828249 | 0.254774797 | 0.693004397 |
| 1.588933891 | 1.138802674 | 0.254785466 | 0.693004397 |
| 0.496001827 | -1.138740142 | 0.254811555 | 0.693004397 |
| 1.009375604 | -1.13872319 | 0.254818627 | 0.693004397 |
| 0.271654466 | 1.138539393 | 0.25489532 | 0.693166605 |
| 0.521721029 | -1.138372036 | 0.254965166 | 0.693310173 |
| 0.153618803 | -1.137944528 | 0.255143646 | 0.693738209 |
| 0.541386818 | 1.137874005 | 0.255173097 | 0.693738209 |
| 1.029569848 | -1.137872407 | 0.255173765 | 0.693738209 |
| 0.943669771 | -1.137739212 | 0.255229394 | 0.693843054 |
| 0.494039047 | -1.137631297 | 0.255274472 | 0.693919201 |
| 0.677838348 | -1.137520482 | 0.255320767 | 0.693958395 |
| 1.404810844 | 1.137515073 | 0.255323027 | 0.693958395 |
| 0.289734545 | 1.137378307 | 0.255380172 | 0.694067315 |
| 1.557588897 | -1.13723735 | 0.255439077 | 0.694141724 |
| 0.1185679 | 1.137231083 | 0.255441696 | 0.694141724 |
| 0.115449683 | 1.137079996 | 0.255504846 | 0.694266558 |
| 0.418103897 | -1.137029583 | 0.255525919 | 0.694266558 |
| 1.457117138 | 1.136987304 | 0.255543593 | 0.694266558 |
| 0.094759416 | 1.136918085 | 0.255572531 | 0.694266558 |
| 0.316504635 | 1.136916932 | 0.255573013 | 0.694266558 |
| 2.515348169 | 1.136836962 | 0.255606449 | 0.694310996 |
| 0.134624663 | -1.136782972 | 0.255629023 | 0.694325929 |
| 0.600153551 | -1.13661153 | 0.255700718 | 0.694472373 |
| 1.06802799 | 1.1365376 | 0.255731638 | 0.694472373 |
| 0.122738862 | 1.136496376 | 0.255748882 | 0.694472373 |
| 0.097131844 | 1.136429886 | 0.255776694 | 0.694472373 |
| 2.023429521 | -1.13641175 | 0.255784281 | 0.694472373 |
| 2.530067665 | -1.136409015 | 0.255785425 | 0.694472373 |
| 0.244063546 | 1.136275583 | 0.255841247 | 0.69451849 |
| 0.147060773 | 1.136253358 | 0.255850545 | 0.69451849 |
| 0.158550724 | -1.136245923 | 0.255853656 | 0.69451849 |
| 0.612229099 | -1.13605037 | 0.255935484 | 0.694671792 |
| 0.249763533 | -1.1360293 | 0.255944302 | 0.694671792 |
| 0.385866956 | 1.135738259 | 0.256066123 | 0.694945864 |
| 1.949148561 | -1.135706388 | 0.256079466 | 0.694945864 |
| 0.281955347 | -1.135634895 | 0.256109399 | 0.694980707 |

| | | | |
| --- | --- | --- | --- |
| 1.431525441 | 1.135520069 | 0.256157478 | 0.695032124 |
| 2.547314818 | 1.135507991 | 0.256162536 | 0.695032124 |
| 0.187033989 | -1.135419067 | 0.256199774 | 0.695072998 |
| 0.177288823 | -1.135390373 | 0.256211792 | 0.695072998 |
| 0.096347678 | -1.135237933 | 0.25627564 | 0.695199824 |
| 1.117390791 | -1.135145885 | 0.256314199 | 0.695258036 |
| 0.26287995 | -1.13502903 | 0.256363155 | 0.69534444 |
| 0.132915728 | 1.134860606 | 0.256433728 | 0.695476177 |
| 0.446486507 | 1.134831475 | 0.256445936 | 0.695476177 |
| 0.56404269 | -1.134785358 | 0.256465262 | 0.695482201 |
| 0.469794611 | -1.134722778 | 0.25649149 | 0.695506937 |
| 0.423522639 | -1.134672244 | 0.256512671 | 0.695517984 |
| 0.289740525 | 1.13457505 | 0.256553412 | 0.695520067 |
| 0.466844281 | 1.134554126 | 0.256562183 | 0.695520067 |
| 0.426783531 | -1.134547982 | 0.256564759 | 0.695520067 |
| 1.941196533 | 1.134272702 | 0.256680176 | 0.695786559 |
| 0.23022575 | 1.134165563 | 0.256725106 | 0.695861958 |
| 0.346350511 | 1.134071248 | 0.256764663 | 0.69590533 |
| 0.185065739 | -1.134045793 | 0.25677534 | 0.69590533 |
| 0.202221302 | -1.133689001 | 0.256925025 | 0.696264591 |
| 1.118511891 | -1.13347699 | 0.257013999 | 0.696459126 |
| 0.245683246 | -1.133431182 | 0.257033225 | 0.696459126 |
| 0.562215537 | -1.133395511 | 0.257048198 | 0.696459126 |
| 0.514028532 | -1.133285439 | 0.257094404 | 0.696501737 |
| 1.097607256 | -1.133257473 | 0.257106145 | 0.696501737 |
| 0.178505816 | 1.133235626 | 0.257115317 | 0.696501737 |
| 0.367948015 | 1.133165683 | 0.257144682 | 0.696534877 |
| 0.129415031 | 1.133095843 | 0.257174007 | 0.69656764 |
| 0.121428337 | -1.133055272 | 0.257191043 | 0.69656764 |
| 0.473580498 | -1.132982212 | 0.257221724 | 0.696571469 |
| 1.104636056 | 1.132970311 | 0.257226721 | 0.696571469 |
| 0.360911166 | 1.132867004 | 0.257270108 | 0.696579413 |
| 1.477772677 | -1.132852191 | 0.25727633 | 0.696579413 |
| 1.058948363 | -1.132840946 | 0.257281053 | 0.696579413 |
| 0.397631618 | -1.1327255 | 0.257329545 | 0.696613109 |
| 1.158729625 | 1.132705182 | 0.257338081 | 0.696613109 |
| 0.463344185 | -1.13263763 | 0.25736646 | 0.696613109 |
| 0.195180828 | 1.132571256 | 0.257394345 | 0.696613109 |
| 0.079620347 | -1.132559846 | 0.257399139 | 0.696613109 |
| 0.786853135 | -1.132511678 | 0.257419377 | 0.696613109 |
| 1.937606814 | -1.132474641 | 0.25743494 | 0.696613109 |
| 1.614796446 | 1.132465149 | 0.257438928 | 0.696613109 |
| 0.36826166 | -1.132444275 | 0.2574477 | 0.696613109 |
| 0.880361618 | 1.132296095 | 0.257509971 | 0.696729264 |
| 0.330234693 | 1.132260575 | 0.2575249 | 0.696729264 |

| | | | |
|---|---|---|---|
| 0.440582736 | 1.132134411 | 0.25757793 | 0.696744441 |
| 0.428716689 | -1.132118046 | 0.257584809 | 0.696744441 |
| 2.557421478 | -1.132089481 | 0.257596817 | 0.696744441 |
| 0.541788293 | -1.132084153 | 0.257599057 | 0.696744441 |
| 0.471206518 | 1.132029139 | 0.257622184 | 0.696760644 |
| 0.588664859 | -1.131859026 | 0.257693707 | 0.696907726 |
| 0.339270948 | -1.131702281 | 0.257759622 | 0.696975139 |
| 0.264889131 | -1.131662747 | 0.257776249 | 0.696975139 |
| 0.134536623 | 1.131643352 | 0.257784406 | 0.696975139 |
| 0.368376478 | 1.1316367 | 0.257787204 | 0.696975139 |
| 0.154825787 | 1.131534741 | 0.25783009 | 0.697007481 |
| 0.469438427 | -1.131503982 | 0.257843028 | 0.697007481 |
| 0.234698461 | 1.131457189 | 0.257862713 | 0.697007481 |
| 1.994741555 | -1.131445241 | 0.257867739 | 0.697007481 |
| 0.446356495 | -1.131282178 | 0.257936343 | 0.697146569 |
| 0.172753094 | 1.131174897 | 0.257981485 | 0.697213527 |
| 0.064440015 | -1.131088826 | 0.258017707 | 0.697213527 |
| 0.347982434 | 1.130951764 | 0.258075394 | 0.697213527 |
| 0.121341839 | 1.130904146 | 0.258095438 | 0.697213527 |
| 1.502229413 | -1.13089734 | 0.258098303 | 0.697213527 |
| 1.502229413 | -1.13089734 | 0.258098303 | 0.697213527 |
| 1.502229413 | -1.13089734 | 0.258098303 | 0.697213527 |
| 1.502229413 | -1.13089734 | 0.258098303 | 0.697213527 |
| 0.38845519 | -1.13079332 | 0.258142092 | 0.69728549 |
| 0.197945048 | -1.130687948 | 0.258186456 | 0.697358993 |
| 0.308379553 | -1.13061752 | 0.25821611 | 0.69739276 |
| 1.029275269 | 1.130393048 | 0.258310642 | 0.697601733 |
| 1.027525866 | -1.130236265 | 0.258376682 | 0.697704455 |
| 0.349409896 | 1.130189695 | 0.258396301 | 0.697704455 |
| 0.341441007 | -1.130156661 | 0.258410218 | 0.697704455 |
| 0.444554757 | -1.130139804 | 0.25841732 | 0.697704455 |
| 0.301062863 | 1.130062967 | 0.258449693 | 0.697745525 |
| 1.111740871 | -1.129969953 | 0.258488886 | 0.697805001 |
| 0.20644972 | -1.129875801 | 0.258528562 | 0.697859346 |
| 1.045104368 | 1.129833021 | 0.258546591 | 0.697859346 |
| 0.124930937 | -1.129799997 | 0.258560509 | 0.697859346 |
| 0.317771677 | 1.129622472 | 0.258635338 | 0.698001537 |
| 0.715181368 | 1.129563713 | 0.258660108 | 0.698001537 |
| 0.19044273 | -1.129548993 | 0.258666314 | 0.698001537 |
| 0.115307357 | -1.129512114 | 0.258681862 | 0.698001537 |
| 0.353220108 | 1.129170458 | 0.258825933 | 0.698293313 |
| 0.258497647 | -1.12913491 | 0.258840927 | 0.698293313 |
| 0.600347171 | -1.129133503 | 0.25884152 | 0.698293313 |
| 2.590012806 | -1.129071756 | 0.258867565 | 0.698317241 |
| 0.109119599 | 1.12902766 | 0.258886166 | 0.698321085 |

| | | | |
|---|---|---|---|
| 0.40018357 | 1.128962806 | 0.258913524 | 0.698348552 |
| 0.122368666 | 1.128764016 | 0.258997396 | 0.698528433 |
| 2.457997525 | -1.128665336 | 0.259039037 | 0.6985944 |
| 1.953713047 | 1.128322923 | 0.259183566 | 0.698846816 |
| 1.953713047 | 1.128322923 | 0.259183566 | 0.698846816 |
| 2.046496596 | -1.128321425 | 0.259184199 | 0.698846816 |
| 0.461401538 | -1.127999502 | 0.259320129 | 0.699130929 |
| 0.598284286 | 1.127919674 | 0.259353844 | 0.699130929 |
| 2.033035099 | -1.127888371 | 0.259367066 | 0.699130929 |
| 0.713996706 | 1.127869041 | 0.25937523 | 0.699130929 |
| 0.472424787 | -1.127868294 | 0.259375546 | 0.699130929 |
| 0.162516961 | 1.127641385 | 0.259471401 | 0.699278204 |
| 3.258951351 | -1.127496975 | 0.259532419 | 0.699278204 |
| 0.131261096 | -1.127453543 | 0.259550772 | 0.699278204 |
| 0.08388105 | -1.127436714 | 0.259557884 | 0.699278204 |
| 0.225502274 | 1.127367137 | 0.259587288 | 0.699278204 |
| 0.360573396 | -1.127357329 | 0.259591433 | 0.699278204 |
| 2.059921284 | -1.127350185 | 0.259594452 | 0.699278204 |
| 0.41019099 | 1.127285749 | 0.259621686 | 0.699278204 |
| 0.468636621 | 1.127280788 | 0.259623783 | 0.699278204 |
| 0.167504243 | -1.127271782 | 0.259627589 | 0.699278204 |
| 0.244919071 | 1.12720202 | 0.259657077 | 0.699278204 |
| 0.841809921 | -1.127195525 | 0.259659822 | 0.699278204 |
| 0.145116404 | 1.127194437 | 0.259660282 | 0.699278204 |
| 0.106159971 | -1.12714822 | 0.259679819 | 0.699278204 |
| 0.347255894 | 1.127128465 | 0.25968817 | 0.699278204 |
| 0.154771614 | -1.126896297 | 0.259786329 | 0.699490573 |
| 0.095756669 | -1.12686055 | 0.259801445 | 0.699490573 |
| 0.333158463 | -1.126777614 | 0.259836518 | 0.69953868 |
| 0.322046447 | -1.126537182 | 0.259938212 | 0.699766127 |
| 0.554676837 | 1.126258138 | 0.260056271 | 0.700037598 |
| 0.50177533 | -1.12602876 | 0.260153346 | 0.700228166 |
| 1.985770936 | -1.126004924 | 0.260163435 | 0.700228166 |
| 1.190223761 | -1.125936253 | 0.260192503 | 0.700228166 |
| 0.374905716 | -1.125928098 | 0.260195955 | 0.700228166 |
| 0.144211495 | -1.125840655 | 0.260232972 | 0.700248358 |
| 0.901893336 | 1.125829006 | 0.260237904 | 0.700248358 |
| 0.188722386 | -1.12571459 | 0.260286346 | 0.70030326 |
| 1.124136306 | -1.125680906 | 0.260300609 | 0.70030326 |
| 0.091461698 | -1.12564426 | 0.260316126 | 0.70030326 |
| 0.569833164 | 1.125605487 | 0.260332544 | 0.70030326 |
| 0.715060325 | 1.125558108 | 0.260352608 | 0.70030326 |
| 0.47148493 | -1.125536751 | 0.260361653 | 0.70030326 |
| 0.125011757 | 1.125447163 | 0.260399595 | 0.700358983 |
| 0.29837711 | 1.125328086 | 0.260450032 | 0.70038095 |

| | | | |
| --- | --- | --- | --- |
| 2.610294732 | -1.125310236 | 0.260457594 | 0.70038095 |
| 0.112933671 | 1.125305874 | 0.260459441 | 0.70038095 |
| 0.632472067 | 1.125126116 | 0.260535596 | 0.700517551 |
| 0.389831719 | -1.125104629 | 0.2605447 | 0.700517551 |
| 0.132892204 | 1.124871547 | 0.260643471 | 0.700694016 |
| 1.976528432 | 1.124868409 | 0.260644801 | 0.700694016 |
| 0.449712107 | 1.124718506 | 0.260708337 | 0.700818484 |
| 0.193747895 | 1.124442279 | 0.260825444 | 0.701086931 |
| 0.212540917 | 1.124125694 | 0.260959707 | 0.701401451 |
| 0.065359129 | 1.124071309 | 0.260982776 | 0.701417087 |
| 0.664232302 | 1.123935785 | 0.261040269 | 0.701525233 |
| 1.069130662 | 1.123837503 | 0.261081968 | 0.70158004 |
| 0.311393978 | -1.1236866 | 0.261146003 | 0.70158004 |
| 0.160886645 | -1.123654247 | 0.261159733 | 0.70158004 |
| 1.151129689 | -1.123601726 | 0.261182024 | 0.70158004 |
| 0.559806343 | 1.123573103 | 0.261194172 | 0.70158004 |
| 1.56140693 | 1.123539637 | 0.261208376 | 0.70158004 |
| 0.56682361 | 1.12349303 | 0.261228159 | 0.70158004 |
| 1.168663366 | -1.12347912 | 0.261234064 | 0.70158004 |
| 0.532762407 | 1.123473265 | 0.261236549 | 0.70158004 |
| 0.382305662 | -1.12344945 | 0.261246658 | 0.70158004 |
| 0.113948718 | -1.123440459 | 0.261250475 | 0.70158004 |
| 1.091127518 | 1.123391699 | 0.261271174 | 0.701589286 |
| 2.02955651 | -1.123299252 | 0.261310421 | 0.701616459 |
| 0.662909204 | -1.123286569 | 0.261315806 | 0.701616459 |
| 2.450553895 | 1.123183288 | 0.261359659 | 0.701687863 |
| 1.197339596 | 1.123074321 | 0.261405931 | 0.701765754 |
| 0.164919955 | -1.122774273 | 0.261533374 | 0.702033418 |
| 0.270068769 | -1.122758279 | 0.261540169 | 0.702033418 |
| 0.568062492 | 1.122679381 | 0.261573688 | 0.702064055 |
| 0.143123636 | 1.122650126 | 0.261586118 | 0.702064055 |
| 0.454553714 | -1.122521215 | 0.261640893 | 0.702137608 |
| 0.614611066 | -1.122504343 | 0.261648062 | 0.702137608 |
| 0.45596977 | 1.122329102 | 0.261722537 | 0.702212254 |
| 0.13436862 | -1.122271898 | 0.261746851 | 0.702212254 |
| 0.614489936 | 1.122238313 | 0.261761126 | 0.702212254 |
| 0.606442505 | 1.122210106 | 0.261773117 | 0.702212254 |
| 0.212499232 | -1.122192873 | 0.261780442 | 0.702212254 |
| 0.158764913 | 1.122165485 | 0.261792085 | 0.702212254 |
| 0.224267135 | 1.122154448 | 0.261796777 | 0.702212254 |
| 1.530237043 | 1.122110345 | 0.261815526 | 0.702216219 |
| 0.116828446 | 1.121945687 | 0.261885533 | 0.702226923 |
| 0.384463014 | -1.121940572 | 0.261887709 | 0.702226923 |
| 2.506055412 | -1.121937657 | 0.261888948 | 0.702226923 |
| 1.144914404 | -1.121909038 | 0.261901117 | 0.702226923 |

| | | | |
|---|---|---|---|
| 0.462660692 | 1.12189785 | 0.261905875 | 0.702226923 |
| 0.655109796 | 1.121771111 | 0.261959772 | 0.702324904 |
| 0.483616904 | -1.121721141 | 0.261981025 | 0.702324904 |
| 0.208425692 | -1.121682309 | 0.261997541 | 0.702324904 |
| 0.083684195 | 1.121644458 | 0.262013641 | 0.702324904 |
| 0.668320446 | 1.121608848 | 0.262028788 | 0.702324904 |
| 0.094199765 | -1.121519259 | 0.262066899 | 0.702380749 |
| 0.145319262 | -1.121377543 | 0.262127191 | 0.702440228 |
| 0.160931804 | -1.121365223 | 0.262132433 | 0.702440228 |
| 0.095038881 | 1.121345273 | 0.262140921 | 0.702440228 |
| 0.226380069 | -1.121296089 | 0.26216185 | 0.702450012 |
| 0.326058158 | 1.121206029 | 0.262200174 | 0.70247743 |
| 2.011013693 | 1.12119084 | 0.262206638 | 0.70247743 |
| 1.110443573 | 1.120926293 | 0.262319238 | 0.702701907 |
| 0.277613159 | 1.120859469 | 0.262347686 | 0.702701907 |
| 0.315060617 | -1.120808362 | 0.262369444 | 0.702701907 |
| 1.620774588 | 1.12079134 | 0.262376691 | 0.702701907 |
| 1.455138458 | 1.120724696 | 0.262405067 | 0.702701907 |
| 0.274655958 | -1.120691341 | 0.262419269 | 0.702701907 |
| 1.077067158 | 1.12067249 | 0.262427296 | 0.702701907 |
| 0.112169259 | -1.120669213 | 0.262428692 | 0.702701907 |
| 2.518562416 | 1.120539622 | 0.262483878 | 0.702795771 |
| 0.321000085 | -1.120505718 | 0.262498317 | 0.702795771 |
| 0.168911574 | 1.120345307 | 0.262566642 | 0.702928623 |
| 1.467224685 | -1.120277656 | 0.26259546 | 0.702928623 |
| 0.165986907 | 1.120267459 | 0.262599805 | 0.702928623 |
| 0.135634551 | -1.119924594 | 0.262745897 | 0.703201058 |
| 0.313970932 | 1.119912936 | 0.262750865 | 0.703201058 |
| 0.802437541 | -1.11990683 | 0.262753467 | 0.703201058 |
| 0.158856338 | 1.119790215 | 0.26280317 | 0.703287783 |
| 0.468300752 | -1.119683697 | 0.262848575 | 0.703351843 |
| 1.911293249 | 1.119606572 | 0.262881454 | 0.703351843 |
| 0.271434851 | -1.119574215 | 0.262895249 | 0.703351843 |
| 1.31594212 | 1.119558026 | 0.262902151 | 0.703351843 |
| 0.177246319 | 1.119531163 | 0.262913604 | 0.703351843 |
| 0.208082352 | -1.119462199 | 0.262943009 | 0.703355723 |
| 0.324001771 | -1.119422004 | 0.262960148 | 0.703355723 |
| 1.555708507 | -1.119406048 | 0.262966952 | 0.703355723 |
| 0.427890487 | -1.119289765 | 0.263016541 | 0.703442081 |
| 0.113253997 | 1.119202809 | 0.263053627 | 0.703494993 |
| 1.523241106 | -1.119125358 | 0.263086663 | 0.703537066 |
| 0.478337645 | 1.118842956 | 0.263207142 | 0.703812956 |
| 0.636375841 | 1.118698491 | 0.263268789 | 0.703821468 |
| 0.117974666 | 1.118685106 | 0.263274501 | 0.703821468 |
| 0.592126574 | -1.11864941 | 0.263289735 | 0.703821468 |

| | | | |
|---|---|---|---|
| 0.533637366 | 1.118595774 | 0.263312627 | 0.703821468 |
| 0.444494543 | -1.118529306 | 0.263340997 | 0.703821468 |
| 0.180485428 | 1.118518189 | 0.263345742 | 0.703821468 |
| 0.254440921 | -1.118498066 | 0.263354332 | 0.703821468 |
| 1.108096147 | -1.118496577 | 0.263354968 | 0.703821468 |
| 0.136319094 | 1.118419675 | 0.263387795 | 0.703821468 |
| 1.482898869 | 1.118418315 | 0.263388376 | 0.703821468 |
| 0.164383829 | -1.118389342 | 0.263400744 | 0.703821468 |
| 0.295859133 | -1.118251557 | 0.26345957 | 0.703886739 |
| 0.438947703 | -1.118251028 | 0.263459796 | 0.703886739 |
| 0.695213621 | -1.118145026 | 0.263505059 | 0.703941978 |
| 0.20757129 | 1.118121514 | 0.263515099 | 0.703941978 |
| 0.554690482 | -1.118012702 | 0.263561569 | 0.703963037 |
| 0.266542639 | 1.117990061 | 0.263571238 | 0.703963037 |
| 2.025628102 | -1.117981428 | 0.263574925 | 0.703963037 |
| 1.191187479 | -1.117833558 | 0.263638086 | 0.704010004 |
| 1.091618503 | -1.117821353 | 0.2636433 | 0.704010004 |
| 0.76615598 | -1.117818645 | 0.263644457 | 0.704010004 |
| 2.003984928 | 1.117606296 | 0.263735179 | 0.704206008 |
| 0.279873659 | -1.117460396 | 0.263797524 | 0.704322669 |
| 0.5852132 | 1.117422976 | 0.263813516 | 0.704322669 |
| 0.764295088 | 1.117302652 | 0.263864942 | 0.704377883 |
| 0.153325705 | 1.117293518 | 0.263868846 | 0.704377883 |
| 0.153359747 | 1.117240103 | 0.263891678 | 0.704392584 |
| 0.496975423 | -1.11717477 | 0.263919606 | 0.704420885 |
| 0.735401892 | -1.117042448 | 0.263976176 | 0.704525624 |
| 0.294195281 | -1.116979562 | 0.264003064 | 0.704551138 |
| 2.570897082 | -1.116793052 | 0.26408282 | 0.704717728 |
| 0.229171713 | 1.116618174 | 0.264157618 | 0.704743258 |
| 1.486262194 | 1.116574765 | 0.264176187 | 0.704743258 |
| 0.369691674 | 1.116553969 | 0.264185083 | 0.704743258 |
| 0.196113584 | 1.116525188 | 0.264197395 | 0.704743258 |
| 0.606815922 | -1.116517794 | 0.264200558 | 0.704743258 |
| 0.440110512 | 1.116487833 | 0.264213375 | 0.704743258 |
| 0.227584546 | -1.116481113 | 0.26421625 | 0.704743258 |
| 0.580991855 | -1.116446509 | 0.264231055 | 0.704743258 |
| 0.28816239 | 1.116395948 | 0.264252687 | 0.704743901 |
| 0.137164629 | 1.116364921 | 0.264265963 | 0.704743901 |
| 2.463744815 | 1.116312079 | 0.264288573 | 0.704757972 |
| 0.266499022 | -1.116268606 | 0.264307176 | 0.704761355 |
| 1.963032393 | 1.116199617 | 0.264336698 | 0.704789432 |
| 0.362400256 | 1.116135751 | 0.264364031 | 0.704789432 |
| 0.586668167 | -1.116122484 | 0.264369709 | 0.704789432 |
| 1.425780977 | -1.115900585 | 0.264464691 | 0.704827109 |
| 0.196332342 | 1.115860054 | 0.264482043 | 0.704827109 |

| | | | |
|---|---|---|---|
| 0.933413584 | 1.115837827 | 0.264491559 | 0.704827109 |
| 0.258582555 | -1.115827277 | 0.264496076 | 0.704827109 |
| 1.202479441 | 1.11581127 | 0.264502929 | 0.704827109 |
| 0.105769722 | -1.115775668 | 0.264518171 | 0.704827109 |
| 1.690272761 | 1.115744566 | 0.264531488 | 0.704827109 |
| 1.591831108 | -1.115730272 | 0.264537609 | 0.704827109 |
| 0.560436175 | -1.115725011 | 0.264539861 | 0.704827109 |
| 0.297134104 | -1.115592372 | 0.264596659 | 0.704921854 |
| 0.201073922 | -1.1155483 | 0.264615533 | 0.704921854 |
| 0.179104351 | 1.115520509 | 0.264627435 | 0.704921854 |
| 0.559579485 | 1.115351887 | 0.264699658 | 0.70506805 |
| 0.105645435 | 1.115228355 | 0.264752578 | 0.705144203 |
| 0.235776844 | -1.115175956 | 0.264775028 | 0.705144203 |
| 0.342746501 | -1.115144582 | 0.264788469 | 0.705144203 |
| 0.284968253 | -1.115123222 | 0.264797621 | 0.705144203 |
| 1.524577127 | -1.115020027 | 0.26484184 | 0.705215765 |
| 0.485733842 | 1.114946331 | 0.264873421 | 0.70525367 |
| 1.454565734 | -1.114866836 | 0.26490749 | 0.705298194 |
| 0.345633668 | -1.114798001 | 0.264936993 | 0.705330557 |
| 0.364725563 | 1.114575298 | 0.265032461 | 0.705538518 |
| 0.283620422 | 1.114490099 | 0.26506899 | 0.705589563 |
| 0.315556856 | -1.114256654 | 0.265169097 | 0.705807756 |
| 0.455651509 | 1.11416478 | 0.265208502 | 0.705807756 |
| 0.15810517 | 1.114142571 | 0.265218028 | 0.705807756 |
| 0.109743784 | 1.114107095 | 0.265233245 | 0.705807756 |
| 0.184066801 | 1.114096579 | 0.265237756 | 0.705807756 |
| 0.12740567 | -1.113971047 | 0.265291608 | 0.705904855 |
| 0.0995979 | 1.113845915 | 0.265345295 | 0.706001506 |
| 0.176678973 | -1.113744906 | 0.265388638 | 0.706070623 |
| 0.772614495 | 1.11345404 | 0.265513477 | 0.706327967 |
| 0.138385372 | -1.113438587 | 0.26552011 | 0.706327967 |
| 0.641662422 | 1.113327891 | 0.265567632 | 0.706364708 |
| 1.111523628 | 1.113325476 | 0.265568669 | 0.706364708 |
| 2.547648737 | -1.113206188 | 0.265619886 | 0.70645472 |
| 0.201014318 | -1.113082621 | 0.265672947 | 0.706534709 |
| 0.121942753 | 1.113055217 | 0.265684716 | 0.706534709 |
| 0.691556422 | -1.113001236 | 0.265707899 | 0.706550147 |
| 0.146488984 | 1.11283063 | 0.265781178 | 0.706698785 |
| 2.10336948 | -1.112776436 | 0.265804458 | 0.706714469 |
| 1.491118801 | -1.112677999 | 0.265846748 | 0.706780688 |
| 0.08215348 | 1.112592547 | 0.265883463 | 0.706831892 |
| 0.128823036 | 1.112545491 | 0.265903682 | 0.706831892 |
| 0.353753039 | 1.112511795 | 0.265918162 | 0.706831892 |
| 0.165018695 | 1.112468405 | 0.265936808 | 0.706835244 |
| 3.261844466 | 1.112325323 | 0.2659983 | 0.706870557 |

| | | | |
|---|---|---|---|
| 3.261844466 | 1.112325323 | 0.2659983 | 0.706870557 |
| 0.289101027 | -1.112288019 | 0.266014333 | 0.706870557 |
| 0.323149169 | 1.112275681 | 0.266019637 | 0.706870557 |
| 0.798386455 | -1.112221658 | 0.266042858 | 0.706886062 |
| 0.389567524 | 1.112038935 | 0.26612141 | 0.707017556 |
| 1.177085515 | 1.112025641 | 0.266127126 | 0.707017556 |
| 0.80566864 | 1.111907822 | 0.266177785 | 0.707087552 |
| 0.312643127 | -1.111883474 | 0.266188255 | 0.707087552 |
| 0.426872167 | -1.111711827 | 0.266262073 | 0.707149736 |
| 0.076601827 | 1.111683378 | 0.266274309 | 0.707149736 |
| 1.629869439 | 1.111674859 | 0.266277973 | 0.707149736 |
| 1.993120347 | -1.111667275 | 0.266281235 | 0.707149736 |
| 0.166551315 | -1.111578837 | 0.266319276 | 0.707162596 |
| 0.486849706 | -1.111575146 | 0.266320864 | 0.707162596 |
| 1.087540233 | 1.11147375 | 0.266364483 | 0.707226217 |
| 1.05591215 | -1.111438583 | 0.266379613 | 0.707226217 |
| 0.507629906 | -1.111322463 | 0.266429574 | 0.707312675 |
| 0.304407451 | 1.111123091 | 0.26651537 | 0.707448058 |
| 0.304407451 | 1.111123091 | 0.26651537 | 0.707448058 |
| 0.109228984 | 1.111055731 | 0.266544361 | 0.707478825 |
| 0.373984343 | -1.110979108 | 0.266577342 | 0.707520176 |
| 0.082703637 | 1.110855194 | 0.266630684 | 0.707611814 |
| 1.028412175 | 1.110818046 | 0.266646677 | 0.707611814 |
| 0.415154273 | -1.110738513 | 0.26668092 | 0.707656496 |
| 0.387229989 | 1.110696035 | 0.266699209 | 0.707658843 |
| 0.16685003 | 1.110595054 | 0.266742693 | 0.707704359 |
| 1.463870185 | 1.110575355 | 0.266751176 | 0.707704359 |
| 0.215406775 | 1.110384601 | 0.266833331 | 0.707747145 |
| 0.299791225 | -1.110349375 | 0.266848504 | 0.707747145 |
| 0.369384645 | 1.110347092 | 0.266849488 | 0.707747145 |
| 0.313401213 | -1.110269771 | 0.266882795 | 0.707747145 |
| 0.367181737 | -1.110248484 | 0.266891966 | 0.707747145 |
| 0.093121933 | 1.110189889 | 0.266917209 | 0.707747145 |
| 0.26397696 | 1.11018801 | 0.266918018 | 0.707747145 |
| 0.455259309 | 1.110178288 | 0.266922207 | 0.707747145 |
| 0.588030631 | -1.11016615 | 0.266927436 | 0.707747145 |
| 0.447408033 | 1.110133796 | 0.266941376 | 0.707747145 |
| 0.169794669 | -1.110030342 | 0.266985952 | 0.707819173 |
| 0.447512915 | 1.109936917 | 0.267026211 | 0.707879747 |
| 0.087454852 | -1.109796671 | 0.267086654 | 0.707993199 |
| 0.465707549 | -1.109756812 | 0.267103834 | 0.707993199 |
| 3.202671301 | -1.10968739 | 0.267133759 | 0.70802636 |
| 2.543458184 | -1.109580842 | 0.267179691 | 0.70810194 |
| 0.829211202 | 1.109467151 | 0.267228708 | 0.708162144 |
| 0.335721887 | 1.109447359 | 0.267237242 | 0.708162144 |

| | | | |
|---|---|---|---|
| 1.609495954 | -1.109381429 | 0.267265671 | 0.708191321 |
| 0.409706803 | -1.109214665 | 0.267337588 | 0.708335721 |
| 0.927834669 | 1.109093216 | 0.267389971 | 0.708422975 |
| 0.9035941 | -1.109057525 | 0.267405367 | 0.708422975 |
| 0.537583016 | -1.108981033 | 0.267438364 | 0.708464231 |
| 0.885847975 | 1.108543239 | 0.267627276 | 0.708911371 |
| 0.347110741 | -1.108489873 | 0.26765031 | 0.708911371 |
| 0.264738407 | 1.108465332 | 0.267660903 | 0.708911371 |
| 0.31685671 | -1.108428275 | 0.267676899 | 0.708911371 |
| 2.497325536 | 1.108373411 | 0.267700583 | 0.708927917 |
| 0.444462302 | -1.108260811 | 0.267749195 | 0.708988493 |
| 0.580288116 | -1.108239645 | 0.267758333 | 0.708988493 |
| 1.108560224 | 1.108188533 | 0.267780402 | 0.709000755 |
| 0.162457081 | 1.108135654 | 0.267803235 | 0.709013884 |
| 0.761344739 | -1.108094411 | 0.267821045 | 0.709013884 |
| 0.10055641 | -1.108011876 | 0.267856687 | 0.709013884 |
| 0.223343595 | -1.107988708 | 0.267866693 | 0.709013884 |
| 0.448177678 | 1.107937278 | 0.267888905 | 0.709013884 |
| 0.195709387 | -1.107934761 | 0.267889992 | 0.709013884 |
| 1.032343732 | 1.107784738 | 0.267954793 | 0.709053192 |
| 0.476918631 | -1.107773366 | 0.267959705 | 0.709053192 |
| 1.559941095 | 1.107711663 | 0.267986361 | 0.709053192 |
| 1.433388205 | -1.107704592 | 0.267989415 | 0.709053192 |
| 0.288813423 | 1.107673313 | 0.268002929 | 0.709053192 |
| 0.284340145 | 1.107655933 | 0.268010437 | 0.709053192 |
| 0.332783808 | 1.107617783 | 0.26802692 | 0.709053192 |
| 0.594543769 | -1.107219818 | 0.268198901 | 0.70935454 |
| 0.233351724 | -1.107197103 | 0.26820872 | 0.70935454 |
| 0.585714362 | 1.10712964 | 0.268237882 | 0.70935454 |
| 1.138886918 | 1.10712197 | 0.268241198 | 0.70935454 |
| 0.08826365 | -1.107101545 | 0.268250027 | 0.70935454 |
| 1.949739254 | 1.107061337 | 0.26826741 | 0.70935454 |
| 0.387091874 | 1.107042436 | 0.268275581 | 0.70935454 |
| 0.320653832 | -1.107031276 | 0.268280406 | 0.70935454 |
| 0.520520868 | 1.106949678 | 0.268315686 | 0.709366741 |
| 0.721798422 | -1.106939897 | 0.268319915 | 0.709366741 |
| 0.557674132 | -1.106830541 | 0.268367201 | 0.709368071 |
| 0.155126482 | -1.106827201 | 0.268368646 | 0.709368071 |
| 0.346168214 | 1.106817687 | 0.26837276 | 0.709368071 |
| 0.52300849 | 1.106723147 | 0.268413645 | 0.709389857 |
| 1.447446089 | 1.106682322 | 0.268431301 | 0.709389857 |
| 0.265975136 | -1.106677596 | 0.268433345 | 0.709389857 |
| 0.114590923 | 1.106592184 | 0.268470288 | 0.709441373 |
| 1.584595343 | -1.106311392 | 0.268591763 | 0.709716247 |
| 0.412345626 | -1.10577951 | 0.268821966 | 0.710235883 |

| | | | |
|---|---|---|---|
| 0.134953417 | 1.105776299 | 0.268823356 | 0.710235883 |
| 0.604100807 | 1.105731777 | 0.268842632 | 0.710240658 |
| 0.08115835 | 1.105513774 | 0.268937029 | 0.710375143 |
| 1.151389949 | -1.105507166 | 0.268939891 | 0.710375143 |
| 0.675262672 | -1.10545476 | 0.268962587 | 0.710375143 |
| 0.69883001 | -1.105452824 | 0.268963425 | 0.710375143 |
| 0.373791346 | 1.105319129 | 0.269021332 | 0.710441806 |
| 0.226791839 | 1.105275123 | 0.269040394 | 0.710441806 |
| 0.300639888 | 1.105269337 | 0.2690429 | 0.710441806 |
| 0.155613959 | -1.105168201 | 0.269086713 | 0.710441806 |
| 0.552219815 | -1.10515718 | 0.269091487 | 0.710441806 |
| 0.188517091 | 1.105152518 | 0.269093507 | 0.710441806 |
| 0.241732203 | -1.105063496 | 0.269132077 | 0.710497499 |
| 1.947105961 | 1.104879875 | 0.269211644 | 0.710661409 |
| 0.387762232 | 1.104716996 | 0.269282236 | 0.71069151 |
| 0.61311988 | -1.104588037 | 0.269338137 | 0.71069151 |
| 2.572956957 | -1.104556923 | 0.269351625 | 0.71069151 |
| 0.525918461 | -1.104542948 | 0.269357684 | 0.71069151 |
| 2.466700284 | -1.104510128 | 0.269371913 | 0.71069151 |
| 0.173177026 | 1.104494459 | 0.269378706 | 0.71069151 |
| 0.174292315 | -1.104461885 | 0.269392829 | 0.71069151 |
| 1.526885037 | 1.104424917 | 0.269408857 | 0.71069151 |
| 1.548789064 | 1.104403928 | 0.269417958 | 0.71069151 |
| 0.047889756 | 1.104380802 | 0.269427985 | 0.71069151 |
| 0.22872864 | 1.104377437 | 0.269429444 | 0.71069151 |
| 0.259603579 | 1.104309821 | 0.269458764 | 0.71069151 |
| 0.615464039 | -1.104302044 | 0.269462137 | 0.71069151 |
| 0.438424769 | 1.104289068 | 0.269467763 | 0.71069151 |
| 0.174254098 | -1.104032554 | 0.269579016 | 0.710825547 |
| 0.284230776 | -1.10402182 | 0.269583673 | 0.710825547 |
| 0.454146594 | -1.104018859 | 0.269584957 | 0.710825547 |
| 2.018642191 | -1.104010652 | 0.269588517 | 0.710825547 |
| 2.511730287 | 1.103874232 | 0.269647698 | 0.710935484 |
| 0.151619544 | -1.10381051 | 0.269675345 | 0.710962273 |
| 0.397970749 | -1.103604572 | 0.269764707 | 0.711117391 |
| 0.495633988 | -1.103594303 | 0.269769163 | 0.711117391 |
| 3.232179945 | 1.103498754 | 0.269810633 | 0.711180596 |
| 0.139771734 | -1.103263855 | 0.269912598 | 0.711403243 |
| 2.477395421 | 1.103187431 | 0.269945778 | 0.711444575 |
| 0.902418091 | -1.103057941 | 0.270002004 | 0.711529384 |
| 0.522353996 | 1.103032715 | 0.270012958 | 0.711529384 |
| 0.482062753 | -1.10290718 | 0.270067476 | 0.711584531 |
| 1.970081116 | -1.102903925 | 0.270068889 | 0.711584531 |
| 0.423761591 | -1.102847803 | 0.270093265 | 0.711602642 |
| 0.358550111 | -1.102795343 | 0.270116051 | 0.711616562 |

| | | | |
| ---: | ---: | ---: | ---: |
| 0.483541346 | 1.102706182 | 0.270154781 | 0.711672482 |
| 0.243150575 | 1.102459322 | 0.270262034 | 0.711908893 |
| 2.638768579 | -1.102344698 | 0.270311844 | 0.71193112 |
| 3.210714305 | -1.102341793 | 0.270313107 | 0.71193112 |
| 0.573244261 | -1.102289121 | 0.270335997 | 0.71193112 |
| 0.632697779 | 1.10227698 | 0.270341274 | 0.71193112 |
| 0.980909381 | -1.102214409 | 0.270368469 | 0.71193112 |
| 0.332602359 | 1.102152269 | 0.270395479 | 0.71193112 |
| 2.503041029 | -1.102091415 | 0.270421931 | 0.71193112 |
| 0.283896832 | -1.102060023 | 0.270435578 | 0.71193112 |
| 2.039901123 | 1.10204724 | 0.270441135 | 0.71193112 |
| 0.163954051 | 1.102037029 | 0.270445574 | 0.71193112 |
| 0.135925732 | -1.101963531 | 0.270477527 | 0.711966418 |
| 0.427592777 | -1.10192563 | 0.270494005 | 0.711966418 |
| 0.65214567 | -1.101864789 | 0.270520459 | 0.711989954 |
| 1.490102099 | 1.1017048 | 0.27059003 | 0.712126961 |
| 0.155681417 | 1.101547123 | 0.270658607 | 0.712227835 |
| 0.410992515 | -1.101535797 | 0.270663533 | 0.712227835 |
| 0.642279797 | -1.101495846 | 0.270680912 | 0.712227835 |
| 0.592808895 | -1.101343781 | 0.270747064 | 0.712355796 |
| 0.151467995 | 1.101225531 | 0.270798513 | 0.712423529 |
| 0.694871092 | 1.10114221 | 0.270834769 | 0.712423529 |
| 0.082487247 | -1.101099802 | 0.270853223 | 0.712423529 |
| 0.108482448 | 1.101086378 | 0.270859065 | 0.712423529 |
| 0.105219583 | -1.101083268 | 0.270860419 | 0.712423529 |
| 0.159156293 | -1.100880384 | 0.270948721 | 0.712536965 |
| 0.25005689 | -1.100878304 | 0.270949626 | 0.712536965 |
| 0.274741209 | -1.10086338 | 0.270956122 | 0.712536965 |
| 0.076382679 | 1.100719772 | 0.271018638 | 0.712634176 |
| 0.455758556 | -1.10062542 | 0.271059717 | 0.712634176 |
| 0.430570226 | -1.100620107 | 0.271062031 | 0.712634176 |
| 0.276013116 | -1.100614007 | 0.271064687 | 0.712634176 |
| 0.550585398 | 1.10057717 | 0.271080726 | 0.712634176 |
| 0.099890934 | -1.100529677 | 0.271101407 | 0.712642464 |
| 0.12766164 | -1.100334734 | 0.271186304 | 0.712811425 |
| 0.411960935 | 1.100301575 | 0.271200746 | 0.712811425 |
| 1.103973594 | -1.100237198 | 0.271228787 | 0.712839045 |
| 0.480722511 | -1.10016313 | 0.271261052 | 0.712860687 |
| 0.630999448 | 1.100101604 | 0.271287855 | 0.712860687 |
| 0.257518276 | 1.100030214 | 0.271318958 | 0.712860687 |
| 0.310939361 | 1.100017953 | 0.2713243 | 0.712860687 |
| 1.470696667 | -1.100017064 | 0.271324687 | 0.712860687 |
| 0.4041105 | -1.099891533 | 0.271379384 | 0.712958323 |
| 0.087993669 | -1.099801208 | 0.271418746 | 0.71301566 |
| 0.4593973 | -1.099708002 | 0.271459367 | 0.713031807 |

| | | | |
|---|---|---|---|
| 1.056395991 | -1.099706625 | 0.271459967 | 0.713031807 |
| 0.250676815 | -1.099617064 | 0.271499004 | 0.713088275 |
| 1.921251462 | 1.099521327 | 0.271540737 | 0.713110783 |
| 1.397689197 | 1.099476825 | 0.271560137 | 0.713110783 |
| 0.203703176 | 1.099452716 | 0.271570648 | 0.713110783 |
| 3.284789775 | -1.09943647 | 0.27157773 | 0.713110783 |
| 1.238025781 | 1.099209611 | 0.271676648 | 0.713322223 |
| 0.276460506 | -1.099171326 | 0.271693343 | 0.713322223 |
| 1.064674306 | -1.098887752 | 0.27181703 | 0.713600878 |
| 0.124029148 | -1.09863063 | 0.271929212 | 0.713844032 |
| 0.656387427 | -1.09859499 | 0.271944764 | 0.713844032 |
| 0.137485009 | -1.09852365 | 0.271975896 | 0.713879664 |
| 1.598672149 | -1.098363605 | 0.272045748 | 0.714011852 |
| 0.163199301 | -1.098327792 | 0.272061381 | 0.714011852 |
| 0.278924163 | -1.098209528 | 0.272113007 | 0.7140369 |
| 1.491421275 | -1.098200031 | 0.272117153 | 0.7140369 |
| 0.238244462 | -1.098185238 | 0.272123611 | 0.7140369 |
| 0.169207842 | -1.098067802 | 0.272174884 | 0.714101269 |
| 1.091734566 | -1.098048597 | 0.272183269 | 0.714101269 |
| 0.226273965 | 1.098006884 | 0.272201483 | 0.714102975 |
| 0.186331167 | 1.097810676 | 0.272287169 | 0.714177683 |
| 0.2807507 | -1.097796213 | 0.272293486 | 0.714177683 |
| 0.572874389 | 1.09779569 | 0.272293714 | 0.714177683 |
| 0.7317248 | -1.097758061 | 0.272310149 | 0.714177683 |
| 0.184855588 | 1.097740572 | 0.272317788 | 0.714177683 |
| 0.10262341 | -1.09764784 | 0.272358294 | 0.714237844 |
| 0.187065223 | 1.097518006 | 0.272415014 | 0.714340511 |
| 0.099029024 | -1.097341015 | 0.272492348 | 0.714452454 |
| 0.78849319 | 1.097289556 | 0.272514835 | 0.714452454 |
| 1.605096319 | -1.097247477 | 0.272533224 | 0.714452454 |
| 0.618645121 | 1.097223552 | 0.27254368 | 0.714452454 |
| 2.527103943 | 1.09721924 | 0.272545565 | 0.714452454 |
| 0.17412571 | 1.097090501 | 0.272601832 | 0.714553884 |
| 0.484896938 | 1.096969055 | 0.27265492 | 0.714617272 |
| 2.516875233 | 1.096954764 | 0.272661167 | 0.714617272 |
| 1.069499595 | 1.096809656 | 0.272724608 | 0.714701558 |
| 0.424913909 | -1.096800793 | 0.272728483 | 0.714701558 |
| 0.15783814 | 1.096530294 | 0.272846774 | 0.714943657 |
| 0.214008159 | -1.096509115 | 0.272856036 | 0.714943657 |
| 0.217243827 | -1.096383197 | 0.272911114 | 0.715041892 |
| 0.491453991 | -1.096240953 | 0.272973342 | 0.715158847 |
| 0.525067974 | 1.096170399 | 0.273004211 | 0.715193635 |
| 0.342564835 | -1.096096539 | 0.273036529 | 0.715232215 |
| 0.395993584 | 1.095921736 | 0.273113026 | 0.71538651 |
| 0.254089105 | 1.095866512 | 0.273137196 | 0.715403731 |

| | | | |
|---|---|---|---|
| 0.317583066 | -1.095633852 | 0.273239041 | 0.715595937 |
| 1.126659298 | -1.09561846 | 0.27324578 | 0.715595937 |
| 0.059560509 | 1.095532226 | 0.273283535 | 0.715648717 |
| 0.269738385 | 1.095464117 | 0.273313357 | 0.715680717 |
| 0.605149978 | -1.095321172 | 0.273375955 | 0.715766966 |
| 2.00359929 | -1.095308501 | 0.273381505 | 0.715766966 |
| 1.952295236 | -1.095210162 | 0.273424575 | 0.715833635 |
| 0.755339508 | -1.095136262 | 0.273456944 | 0.715868506 |
| 0.241372161 | 1.095099362 | 0.273473108 | 0.715868506 |
| 0.424930096 | 1.094976408 | 0.273526972 | 0.715871231 |
| 0.192334644 | -1.094972481 | 0.273528693 | 0.715871231 |
| 0.264040071 | -1.094930191 | 0.273547221 | 0.715871231 |
| 0.122103039 | -1.09492285 | 0.273550438 | 0.715871231 |
| 0.498464507 | 1.094835572 | 0.273588679 | 0.715871231 |
| 0.3035128 | 1.094817218 | 0.273596722 | 0.715871231 |
| 0.304874544 | -1.094815671 | 0.273597399 | 0.715871231 |
| 0.089662738 | -1.094665414 | 0.273663246 | 0.715997443 |
| 0.186080944 | 1.094412258 | 0.27377421 | 0.716123962 |
| 0.274650905 | 1.09439191 | 0.273783131 | 0.716123962 |
| 0.6174223 | 1.094371325 | 0.273792155 | 0.716123962 |
| 0.544340793 | 1.094363899 | 0.27379541 | 0.716123962 |
| 1.251782878 | -1.094354183 | 0.27379967 | 0.716123962 |
| 0.145280733 | 1.094231264 | 0.273853563 | 0.716218845 |
| 0.236810114 | 1.0941232 | 0.273900949 | 0.716261032 |
| 1.089606037 | -1.094087738 | 0.2739165 | 0.716261032 |
| 1.265184716 | -1.094073956 | 0.273922544 | 0.716261032 |
| 0.200447424 | -1.094019992 | 0.27394621 | 0.71627685 |
| 1.096045276 | -1.093946583 | 0.273978406 | 0.716314967 |
| 0.155203897 | 1.093782339 | 0.274050452 | 0.716363938 |
| 0.230389374 | -1.093777915 | 0.274052392 | 0.716363938 |
| 0.115240357 | -1.093717182 | 0.274079036 | 0.716363938 |
| 0.245611373 | -1.093709343 | 0.274082475 | 0.716363938 |
| 1.144811906 | 1.093703057 | 0.274085233 | 0.716363938 |
| 0.763270064 | 1.093625537 | 0.274119245 | 0.716381775 |
| 0.656872134 | -1.09360666 | 0.274127527 | 0.716381775 |
| 0.83455707 | -1.093567027 | 0.274144917 | 0.716381775 |
| 0.191576647 | 1.09344135 | 0.274200067 | 0.716479841 |
| 1.162139307 | -1.093378752 | 0.274227539 | 0.716505576 |
| 0.278645347 | 1.093276462 | 0.274272434 | 0.71657683 |
| 0.556769487 | -1.093179589 | 0.274314957 | 0.716630991 |
| 1.14210182 | -1.093148929 | 0.274328416 | 0.716630991 |
| 0.819586125 | 1.093080798 | 0.274358326 | 0.716663079 |
| 0.091145873 | -1.093013306 | 0.274387958 | 0.716671297 |
| 0.476352779 | -1.092960704 | 0.274411053 | 0.716671297 |
| 0.166163662 | -1.092944751 | 0.274418058 | 0.716671297 |

| | | | |
|---|---|---|---|
| 1.944900254 | 1.092883222 | 0.274445076 | 0.716671297 |
| 0.266927345 | 1.092838783 | 0.27446459 | 0.716671297 |
| 0.640621782 | 1.092832765 | 0.274467233 | 0.716671297 |
| 0.157924543 | 1.092765108 | 0.274496945 | 0.71670285 |
| 0.571589333 | -1.092657307 | 0.274544291 | 0.71678044 |
| 0.159670819 | -1.092504249 | 0.274611524 | 0.716909936 |
| 0.179753988 | 1.092412206 | 0.27465196 | 0.716955306 |
| 0.283583487 | -1.092384414 | 0.274664171 | 0.716955306 |
| 0.275867794 | 1.092334912 | 0.27468592 | 0.716966049 |
| 0.288155325 | -1.092226014 | 0.274733771 | 0.717005289 |
| 1.516830236 | 1.092220432 | 0.274736224 | 0.717005289 |
| 0.58427408 | -1.092151996 | 0.274766298 | 0.71703775 |
| 0.301460039 | 1.092107846 | 0.274785701 | 0.717042361 |
| 0.143719698 | -1.091863314 | 0.274893185 | 0.717222871 |
| 1.257865472 | -1.091850037 | 0.274899022 | 0.717222871 |
| 0.407491933 | 1.09176345 | 0.274937088 | 0.717222871 |
| 0.239410007 | 1.091735586 | 0.274949339 | 0.717222871 |
| 0.314006375 | -1.091720644 | 0.274955908 | 0.717222871 |
| 2.012584972 | -1.091709705 | 0.274960718 | 0.717222871 |
| 0.650165387 | -1.091615796 | 0.27500201 | 0.717280795 |
| 0.553894754 | 1.09157896 | 0.275018208 | 0.717280795 |
| 1.53445207 | -1.091485571 | 0.275059278 | 0.717341893 |
| 0.876659702 | -1.091276285 | 0.275151329 | 0.717448718 |
| 0.163668673 | 1.091251459 | 0.275162251 | 0.717448718 |
| 0.167357517 | 1.091241343 | 0.2751667 | 0.717448718 |
| 0.412990077 | 1.091169299 | 0.275198394 | 0.717448718 |
| 1.886306861 | -1.091167156 | 0.275199337 | 0.717448718 |
| 0.361360799 | 1.091151751 | 0.275206115 | 0.717448718 |
| 0.80734476 | -1.090908037 | 0.27531335 | 0.717682259 |
| 0.211028676 | -1.090748428 | 0.275383595 | 0.717819348 |
| 0.421874676 | -1.090615976 | 0.275441897 | 0.717925293 |
| 0.15813986 | -1.090401796 | 0.275536191 | 0.718093752 |
| 1.992228811 | -1.090364194 | 0.275552748 | 0.718093752 |
| 2.034947043 | -1.090326581 | 0.27556931 | 0.718093752 |
| 0.189610217 | 1.090245202 | 0.275605146 | 0.718093752 |
| 0.094680392 | -1.090230722 | 0.275611524 | 0.718093752 |
| 0.178980334 | -1.090178729 | 0.275634421 | 0.718093752 |
| 0.471099286 | 1.090140473 | 0.27565127 | 0.718093752 |
| 0.332600802 | 1.090130306 | 0.275655748 | 0.718093752 |
| 0.626380449 | -1.090088547 | 0.275674141 | 0.718093752 |
| 1.088966413 | 1.090068101 | 0.275683147 | 0.718093752 |
| 0.25143255 | -1.090018427 | 0.275705027 | 0.71810474 |
| 0.440194384 | -1.089933089 | 0.27574262 | 0.718123356 |
| 0.382103234 | 1.089915334 | 0.275750441 | 0.718123356 |
| 0.258636356 | -1.08984375 | 0.275781978 | 0.718123356 |

| | | | |
|---|---|---|---|
| 0.170511478 | -1.089817221 | 0.275793666 | 0.718123356 |
| 1.996204265 | -1.089801741 | 0.275800487 | 0.718123356 |
| 0.204844107 | -1.089702422 | 0.275844249 | 0.718191308 |
| 0.152302284 | -1.089528604 | 0.275920848 | 0.718344742 |
| 0.127619867 | 1.089458403 | 0.275951789 | 0.718379295 |
| 1.231533769 | -1.089356019 | 0.275996918 | 0.718433364 |
| 1.439108458 | -1.08933111 | 0.276007899 | 0.718433364 |
| 1.620131816 | 1.089194874 | 0.276067959 | 0.718543696 |
| 0.272673269 | -1.089130266 | 0.276096445 | 0.718571838 |
| 0.241486041 | -1.089082523 | 0.276117496 | 0.718580629 |
| 0.822210461 | -1.089036445 | 0.276137814 | 0.71858751 |
| 1.00642492 | -1.088920995 | 0.276188727 | 0.718653426 |
| 0.679431006 | 1.088898845 | 0.276198496 | 0.718653426 |
| 1.044782926 | -1.08871226 | 0.276280794 | 0.718801745 |
| 0.177333957 | -1.088689447 | 0.276290857 | 0.718801745 |
| 0.484676889 | 1.088629976 | 0.276317093 | 0.718807104 |
| 0.470008265 | 1.088604627 | 0.276328276 | 0.718807104 |
| 0.360833502 | -1.088407074 | 0.27641544 | 0.718980044 |
| 1.087184668 | -1.088373793 | 0.276430126 | 0.718980044 |
| 0.542060434 | 1.088199708 | 0.276506953 | 0.719046796 |
| 0.171377634 | 1.08819955 | 0.276507024 | 0.719046796 |
| 1.192907476 | -1.088195421 | 0.276508846 | 0.719046796 |
| 0.366596312 | 1.088092408 | 0.276554315 | 0.719119042 |
| 0.274354692 | -1.087968261 | 0.276609119 | 0.719203397 |
| 0.224015579 | 1.087932824 | 0.276624764 | 0.719203397 |
| 0.187103911 | -1.087898716 | 0.276639823 | 0.719203397 |
| 0.967427494 | 1.087726779 | 0.276715742 | 0.719335274 |
| 0.23574728 | 1.087693947 | 0.276730241 | 0.719335274 |
| 0.425360161 | -1.087663636 | 0.276743626 | 0.719335274 |
| 2.550358964 | -1.087541496 | 0.27679757 | 0.719411958 |
| 1.514548144 | 1.087470728 | 0.276828828 | 0.719411958 |
| 0.842081498 | 1.087450304 | 0.27683785 | 0.719411958 |
| 0.199058505 | 1.087436597 | 0.276843905 | 0.719411958 |
| 0.352102376 | -1.087122718 | 0.276982579 | 0.719726319 |
| 0.260976974 | 1.087031703 | 0.277022799 | 0.719784827 |
| 0.621843734 | 1.086900597 | 0.277080742 | 0.719855084 |
| 0.097468463 | -1.086890401 | 0.277085249 | 0.719855084 |
| 0.550584671 | 1.0867877 | 0.277130645 | 0.719927018 |
| 0.135927681 | -1.086738876 | 0.277152228 | 0.719937087 |
| 0.066195835 | -1.086601412 | 0.277213001 | 0.720048948 |
| 0.650052268 | -1.08647409 | 0.277269298 | 0.720120826 |
| 0.122037576 | -1.086458716 | 0.277276096 | 0.720120826 |
| 0.291162583 | -1.086386909 | 0.277307851 | 0.720138435 |
| 0.146766635 | 1.086363279 | 0.277318301 | 0.720138435 |
| 0.119543242 | -1.086226848 | 0.277378642 | 0.720215023 |

| | | | |
|---|---|---|---|
| 0.803166926 | -1.086174775 | 0.277401675 | 0.720215023 |
| 0.22613643 | -1.086163871 | 0.277406499 | 0.720215023 |
| 0.781399257 | -1.086091235 | 0.27743863 | 0.720215023 |
| 0.432715332 | -1.086057877 | 0.277453387 | 0.720215023 |
| 0.095549961 | 1.086032739 | 0.277464508 | 0.720215023 |
| 1.093219931 | 1.086016275 | 0.277471792 | 0.720215023 |
| 0.761305476 | 1.085928687 | 0.277510544 | 0.720248136 |
| 0.583344255 | -1.085907363 | 0.277519979 | 0.720248136 |
| 0.59700704 | 1.085762144 | 0.277584239 | 0.720273332 |
| 0.780697621 | -1.085706969 | 0.277608656 | 0.720273332 |
| 0.1844785 | -1.085703366 | 0.277610251 | 0.720273332 |
| 0.778261964 | -1.085693665 | 0.277614544 | 0.720273332 |
| 0.477844824 | -1.085646141 | 0.277635578 | 0.720273332 |
| 0.63577616 | -1.085645233 | 0.277635979 | 0.720273332 |
| 0.387251038 | 1.085430605 | 0.277730983 | 0.720460983 |
| 0.158897497 | -1.085401764 | 0.277743751 | 0.720460983 |
| 0.295518854 | -1.085310483 | 0.277784164 | 0.720495603 |
| 0.310970356 | 1.085219227 | 0.277824571 | 0.720495603 |
| 0.541942421 | 1.085208113 | 0.277829492 | 0.720495603 |
| 0.29224403 | -1.08518235 | 0.2778409 | 0.720495603 |
| 0.360187398 | -1.085171505 | 0.277845702 | 0.720495603 |
| 0.438983338 | 1.085044865 | 0.277901785 | 0.720514695 |
| 0.439169254 | 1.08501917 | 0.277913165 | 0.720514695 |
| 0.379498228 | -1.085017469 | 0.277913918 | 0.720514695 |
| 0.545699634 | 1.084975177 | 0.27793265 | 0.720514695 |
| 0.327266559 | 1.084954808 | 0.277941671 | 0.720514695 |
| 0.1483521 | -1.084897236 | 0.277967173 | 0.720534861 |
| 0.142334103 | 1.084850481 | 0.277987883 | 0.720542609 |
| 0.769159587 | -1.084742423 | 0.278035753 | 0.720568337 |
| 0.388169381 | -1.084717176 | 0.278046938 | 0.720568337 |
| 0.657306172 | -1.08469035 | 0.278058823 | 0.720568337 |
| 0.181781339 | -1.084656042 | 0.278074024 | 0.720568337 |
| 0.445804131 | -1.084628058 | 0.278086423 | 0.720568337 |
| 0.121516765 | -1.084452176 | 0.278164361 | 0.720724354 |
| 0.600703918 | 1.084387042 | 0.278193226 | 0.720753215 |
| 0.397448916 | -1.084286205 | 0.27823792 | 0.720823075 |
| 0.387870591 | 1.08419219 | 0.278279594 | 0.720848727 |
| 0.327372337 | 1.084177567 | 0.278286076 | 0.720848727 |
| 0.284923935 | -1.084143879 | 0.27830101 | 0.720848727 |
| 0.515938438 | 1.084021733 | 0.278355163 | 0.720904153 |
| 0.628157118 | 1.084015626 | 0.27835787 | 0.720904153 |
| 0.757788916 | -1.083940705 | 0.27839109 | 0.72092844 |
| 0.701353615 | -1.083914497 | 0.278402711 | 0.72092844 |
| 1.55154314 | 1.083593231 | 0.278545194 | 0.721251464 |
| 0.115777404 | 1.08350746 | 0.278583241 | 0.721285759 |

| | | | |
|---|---|---|---|
| 0.165417597 | 1.083483392 | 0.278593919 | 0.721285759 |
| 0.040883891 | -1.083367059 | 0.278645531 | 0.721373448 |
| 0.247884027 | 1.083289085 | 0.278680128 | 0.721381641 |
| 2.010649486 | -1.083279952 | 0.278684181 | 0.721381641 |
| 0.674535955 | 1.083239261 | 0.278702238 | 0.721382453 |
| 0.279618824 | -1.08304545 | 0.27878825 | 0.721428618 |
| 0.373095453 | -1.083006832 | 0.278805391 | 0.721428618 |
| 0.240385331 | 1.082942213 | 0.278834073 | 0.721428618 |
| 0.30865923 | 1.082930761 | 0.278839157 | 0.721428618 |
| 2.422905731 | 1.082929106 | 0.278839892 | 0.721428618 |
| 0.203917214 | 1.08289832 | 0.278853558 | 0.721428618 |
| 1.641857498 | 1.082892657 | 0.278856072 | 0.721428618 |
| 0.090796015 | -1.082879249 | 0.278862024 | 0.721428618 |
| 1.490339661 | 1.082636574 | 0.278969767 | 0.72164709 |
| 0.282576295 | -1.08260909 | 0.278981971 | 0.72164709 |
| 1.583725144 | 1.082498627 | 0.279031025 | 0.721728063 |
| 0.277452695 | -1.082366052 | 0.279089907 | 0.721834442 |
| 0.108230894 | 1.082233538 | 0.27914877 | 0.72194049 |
| 0.113484021 | 1.082193802 | 0.279166422 | 0.72194049 |
| 1.174780125 | -1.082153346 | 0.279184395 | 0.721941051 |
| 0.189507235 | -1.082040355 | 0.279234597 | 0.722024945 |
| 1.958924052 | -1.081919876 | 0.279288132 | 0.722117449 |
| 0.144309514 | -1.081811681 | 0.279336215 | 0.722195843 |
| 1.99050896 | -1.081438684 | 0.279502022 | 0.722578572 |
| 1.44793699 | 1.081352617 | 0.27954029 | 0.722628309 |
| 0.319022467 | -1.081299218 | 0.279564035 | 0.722628309 |
| 0.951826134 | -1.081275504 | 0.279574581 | 0.722628309 |
| 0.140627422 | -1.081229138 | 0.2795952 | 0.722635664 |
| 0.510052523 | 1.081104635 | 0.279650572 | 0.72268727 |
| 0.143736153 | -1.081104311 | 0.279650716 | 0.72268727 |
| 0.237134322 | 1.081049489 | 0.2796751 | 0.722704349 |
| 0.195384193 | 1.08097536 | 0.279708074 | 0.722743622 |
| 0.262452771 | -1.080881633 | 0.27974977 | 0.722782299 |
| 0.141973004 | 1.080861791 | 0.279758597 | 0.722782299 |
| 0.626629577 | -1.08067402 | 0.279842144 | 0.722927739 |
| 0.19016407 | 1.080623031 | 0.279864833 | 0.722927739 |
| 0.348010472 | 1.080615392 | 0.279868233 | 0.722927739 |
| 0.108614708 | -1.080564534 | 0.279890866 | 0.722940272 |
| 0.302972498 | -1.080499505 | 0.279919807 | 0.722947662 |
| 0.139087684 | -1.0804782 | 0.279929289 | 0.722947662 |
| 1.121977293 | 1.080401316 | 0.27996351 | 0.722990117 |
| 1.051625726 | 1.080321387 | 0.279999089 | 0.722997899 |
| 0.171670044 | 1.080314649 | 0.280002089 | 0.722997899 |
| 2.506427212 | -1.080246156 | 0.28003258 | 0.723000871 |
| 0.231720096 | -1.080205884 | 0.280050509 | 0.723000871 |

| | | | |
|---|---|---|---|
| 0.073536976 | -1.080173588 | 0.280064888 | 0.723000871 |
| 0.443814412 | -1.080152291 | 0.28007437 | 0.723000871 |
| 2.495231456 | -1.080074284 | 0.280109102 | 0.723044624 |
| 0.447986669 | -1.079937638 | 0.280169951 | 0.723146076 |
| 0.769850381 | 1.079906144 | 0.280183977 | 0.723146076 |
| 1.996137915 | 1.079727329 | 0.28026362 | 0.723199414 |
| 0.269985 | -1.079722418 | 0.280265808 | 0.723199414 |
| 1.126956353 | 1.079689876 | 0.280280303 | 0.723199414 |
| 0.252283305 | 1.079674898 | 0.280286976 | 0.723199414 |
| 0.190084456 | 1.079657705 | 0.280294635 | 0.723199414 |
| 0.590316169 | 1.079572591 | 0.280332552 | 0.723199414 |
| 0.410525783 | -1.079420976 | 0.280400104 | 0.723199414 |
| 2.033959841 | -1.079406854 | 0.280406397 | 0.723199414 |
| 0.145846846 | 1.079397201 | 0.280410698 | 0.723199414 |
| 0.508887607 | -1.079290768 | 0.280458127 | 0.723199414 |
| 0.24563611 | -1.079274593 | 0.280465336 | 0.723199414 |
| 0.274554989 | -1.079261145 | 0.280471329 | 0.723199414 |
| 0.19695048 | 1.079244831 | 0.2804786 | 0.723199414 |
| 0.304503796 | -1.079238799 | 0.280481288 | 0.723199414 |
| 0.22058138 | -1.079218351 | 0.280490401 | 0.723199414 |
| 2.038321262 | -1.079188079 | 0.280503893 | 0.723199414 |
| 0.442598183 | -1.079181044 | 0.280507029 | 0.723199414 |
| 0.068584578 | 1.079029097 | 0.280574757 | 0.723275395 |
| 1.627925481 | 1.079021696 | 0.280578056 | 0.723275395 |
| 0.108946113 | -1.078982108 | 0.280595704 | 0.723275395 |
| 0.714961947 | -1.078922963 | 0.280622071 | 0.723275395 |
| 0.186670463 | -1.078915395 | 0.280625445 | 0.723275395 |
| 0.642613773 | -1.078865556 | 0.280647666 | 0.72327945 |
| 0.157872577 | 1.078831315 | 0.280662932 | 0.72327945 |
| 2.029463746 | 1.078792169 | 0.280680387 | 0.72327945 |
| 0.277748329 | -1.078682943 | 0.280729092 | 0.723334705 |
| 0.345857509 | -1.078638123 | 0.28074908 | 0.723334705 |
| 0.216138605 | -1.078624396 | 0.280755201 | 0.723334705 |
| 1.007153369 | -1.07857385 | 0.280777744 | 0.723346946 |
| 0.334528544 | 1.078478014 | 0.280820488 | 0.723411228 |
| 0.203268585 | -1.078427754 | 0.280842907 | 0.723423144 |
| 0.087598281 | 1.077588483 | 0.281217444 | 0.724300277 |
| 1.524796077 | -1.077584884 | 0.281219051 | 0.724300277 |
| 0.345247209 | 1.077522306 | 0.281246991 | 0.724326355 |
| 0.21548603 | 1.077449662 | 0.281279428 | 0.724337193 |
| 0.343148397 | -1.077351782 | 0.281323137 | 0.724337193 |
| 0.172884472 | -1.077289989 | 0.281350733 | 0.724337193 |
| 0.245332364 | -1.077279578 | 0.281355383 | 0.724337193 |
| 0.142350041 | -1.077230806 | 0.281377166 | 0.724337193 |
| 0.77674729 | 1.077229169 | 0.281377897 | 0.724337193 |

| | | | |
|---|---|---|---|
| 0.219131578 | -1.077216985 | 0.281383339 | 0.724337193 |
| 0.380112406 | 1.077186994 | 0.281396735 | 0.724337193 |
| 1.586046659 | -1.077153853 | 0.281411538 | 0.724337193 |
| 0.489741969 | 1.076998001 | 0.281481159 | 0.724470529 |
| 0.16817974 | -1.076697828 | 0.281615283 | 0.724769855 |
| 0.261809772 | -1.076535813 | 0.281687693 | 0.724854227 |
| 0.132282958 | 1.076518556 | 0.281695407 | 0.724854227 |
| 0.146932868 | 1.076492909 | 0.28170687 | 0.724854227 |
| 0.668193088 | 1.076464927 | 0.281719379 | 0.724854227 |
| 0.585540369 | 1.076320021 | 0.281784158 | 0.724975023 |
| 0.370433766 | 1.076221033 | 0.281828415 | 0.725008058 |
| 0.702614476 | 1.076211536 | 0.281832662 | 0.725008058 |
| 1.143054652 | 1.07603476 | 0.281911711 | 0.725165528 |
| 0.758323251 | -1.075859968 | 0.281989888 | 0.72529305 |
| 0.413282739 | 1.075844149 | 0.281996963 | 0.72529305 |
| 0.528212573 | -1.075794579 | 0.282019137 | 0.725304199 |
| 1.625126905 | -1.075746418 | 0.282040682 | 0.725313728 |
| 0.561980289 | 1.075688303 | 0.282066681 | 0.72533471 |
| 0.177940558 | 1.075628431 | 0.282093467 | 0.725357715 |
| 0.156055764 | 1.075510946 | 0.282146034 | 0.725447003 |
| 0.541281493 | 1.075438185 | 0.282178594 | 0.725468061 |
| 0.397170995 | -1.075412896 | 0.282189911 | 0.725468061 |
| 0.424137118 | -1.075305173 | 0.282238121 | 0.725484474 |
| 0.235335504 | -1.075252083 | 0.282261883 | 0.725484474 |
| 2.014019414 | -1.075243376 | 0.28226578 | 0.725484474 |
| 0.308130458 | -1.075232514 | 0.282270642 | 0.725484474 |
| 1.994710803 | 1.075159751 | 0.282303212 | 0.725484474 |
| 0.381995217 | 1.075150138 | 0.282307515 | 0.725484474 |
| 0.387224451 | -1.075119567 | 0.2823212 | 0.725484474 |
| 0.319294866 | -1.075045591 | 0.282354317 | 0.725504489 |
| 0.496519234 | -1.074990903 | 0.282378801 | 0.725504489 |
| 0.149685058 | 1.074955249 | 0.282394764 | 0.725504489 |
| 0.571981925 | -1.074930545 | 0.282405825 | 0.725504489 |
| 0.384296718 | 1.074902887 | 0.282418209 | 0.725504489 |
| 0.508806759 | 1.074346283 | 0.282667508 | 0.726099037 |
| 0.934848922 | -1.074257595 | 0.282707245 | 0.726119511 |
| 0.251503715 | -1.074214026 | 0.282726767 | 0.726119511 |
| 2.496273878 | -1.074208918 | 0.282729056 | 0.726119511 |
| 0.37426981 | -1.074162562 | 0.282749828 | 0.726126991 |
| 0.402779894 | -1.074024298 | 0.282811792 | 0.726240246 |
| 3.27549053 | -1.07390272 | 0.282866284 | 0.726332022 |
| 0.576645051 | -1.073851137 | 0.282889406 | 0.726332022 |
| 0.115676228 | 1.073791633 | 0.282916081 | 0.726332022 |
| 0.339879765 | 1.073773504 | 0.282924208 | 0.726332022 |
| 1.97316939 | 1.073661425 | 0.282974456 | 0.726332022 |

| | | | |
|---|---|---|---|
| 1.97316939 | 1.073661425 | 0.282974456 | 0.726332022 |
| 0.70973857 | 1.073604322 | 0.28300006 | 0.726332022 |
| 0.456619089 | -1.073566594 | 0.283016977 | 0.726332022 |
| 0.636615749 | -1.073532471 | 0.283032278 | 0.726332022 |
| 0.173674574 | -1.073520764 | 0.283037527 | 0.726332022 |
| 0.155912056 | 1.073506242 | 0.28304404 | 0.726332022 |
| 0.394144123 | 1.073185858 | 0.283187735 | 0.726607815 |
| 0.240266457 | -1.073172319 | 0.283193808 | 0.726607815 |
| 0.372388413 | 1.073114375 | 0.283219802 | 0.726607815 |
| 0.42759969 | -1.073107251 | 0.283222998 | 0.726607815 |
| 0.267170558 | 1.072965551 | 0.283286573 | 0.72668359 |
| 0.506416084 | 1.072961746 | 0.28328828 | 0.72668359 |
| 2.491284472 | 1.07283903 | 0.283343346 | 0.726744507 |
| 0.106867208 | -1.072829155 | 0.283347777 | 0.726744507 |
| 0.278614064 | 1.072771457 | 0.28337367 | 0.726765072 |
| 1.404929839 | 1.072655401 | 0.283425758 | 0.726813335 |
| 0.42709882 | -1.072649868 | 0.283428241 | 0.726813335 |
| 0.099147771 | 1.072433992 | 0.283525147 | 0.726995905 |
| 1.478989186 | -1.072409026 | 0.283536356 | 0.726995905 |
| 0.137211583 | -1.072339933 | 0.283567377 | 0.726995905 |
| 1.433176044 | 1.072314319 | 0.283578877 | 0.726995905 |
| 0.193977249 | 1.072257914 | 0.283604204 | 0.726995905 |
| 0.243628861 | 1.07225231 | 0.283606721 | 0.726995905 |
| 0.254099106 | -1.071986908 | 0.283725912 | 0.727212178 |
| 0.481480679 | -1.071984792 | 0.283726863 | 0.727212178 |
| 2.500624975 | -1.071853199 | 0.283785974 | 0.727317835 |
| 0.327306515 | 1.07179288 | 0.283813072 | 0.727341436 |
| 0.121604612 | 1.071743852 | 0.283835098 | 0.727352038 |
| 1.058165831 | -1.07168352 | 0.283862205 | 0.727375657 |
| 0.499666406 | 1.071409087 | 0.283985529 | 0.727596119 |
| 2.552555383 | -1.071378904 | 0.283999094 | 0.727596119 |
| 0.331603621 | -1.071352103 | 0.28401114 | 0.727596119 |
| 2.5111433 | -1.071323397 | 0.284024043 | 0.727596119 |
| 0.125120749 | -1.07129297 | 0.28403772 | 0.727596119 |
| 0.528980405 | -1.071248722 | 0.284057609 | 0.727601228 |
| 0.625272218 | -1.071159953 | 0.284097515 | 0.727657601 |
| 0.588549109 | -1.071098089 | 0.284125327 | 0.727664175 |
| 0.839738986 | 1.071074627 | 0.284135876 | 0.727664175 |
| 2.018478953 | -1.071027785 | 0.284156937 | 0.727672277 |
| 0.21839654 | 1.070910142 | 0.284209835 | 0.727761902 |
| 0.069454297 | -1.070626918 | 0.284337215 | 0.728042225 |
| 1.578826773 | -1.07052061 | 0.284385037 | 0.728118819 |
| 0.355044951 | 1.070263892 | 0.284500543 | 0.728368683 |
| 0.611339548 | -1.070211763 | 0.284524001 | 0.728382875 |
| 0.220889292 | -1.070059754 | 0.284592413 | 0.728500442 |

| | | | |
|---|---|---|---|
| 1.071431446 | 1.069999077 | 0.284619724 | 0.728500442 |
| 0.197757212 | 1.069990292 | 0.284623679 | 0.728500442 |
| 0.278071939 | -1.069920778 | 0.28465497 | 0.72853467 |
| 0.114441519 | 1.069812477 | 0.284703725 | 0.72859582 |
| 0.335841367 | 1.069788093 | 0.284714703 | 0.72859582 |
| 0.235633173 | 1.069555387 | 0.284819485 | 0.72881809 |
| 1.040833502 | -1.069488515 | 0.284849601 | 0.728819069 |
| 0.403739346 | -1.069453156 | 0.284865526 | 0.728819069 |
| 0.184178628 | -1.069435131 | 0.284873645 | 0.728819069 |
| 0.782956388 | 1.069329895 | 0.284921044 | 0.728838526 |
| 1.004413042 | 1.06932261 | 0.284924326 | 0.728838526 |
| 0.294568337 | -1.069298852 | 0.284935028 | 0.728838526 |
| 2.527326793 | -1.069084403 | 0.285031639 | 0.728962263 |
| 0.263183321 | 1.069078876 | 0.285034129 | 0.728962263 |
| 0.218683489 | -1.069072083 | 0.28503719 | 0.728962263 |
| 0.562824066 | 1.068840206 | 0.285141679 | 0.72917582 |
| 0.418264425 | -1.068764772 | 0.285175677 | 0.72917582 |
| 0.822535528 | -1.06873304 | 0.285189979 | 0.72917582 |
| 0.177816297 | 1.068727599 | 0.285192432 | 0.72917582 |
| 2.063251063 | -1.068667967 | 0.285219311 | 0.729183635 |
| 0.281432414 | -1.068641242 | 0.285231357 | 0.729183635 |
| 0.153540852 | 1.068566877 | 0.28526488 | 0.729204008 |
| 2.036290545 | -1.068543993 | 0.285275197 | 0.729204008 |
| 0.27125925 | -1.068392734 | 0.285343393 | 0.729323232 |
| 0.192869516 | -1.068360971 | 0.285357715 | 0.729323232 |
| 0.154069624 | 1.068254998 | 0.285405502 | 0.729399517 |
| 0.105528451 | -1.06805705 | 0.285494778 | 0.729581816 |
| 0.16607776 | -1.067974187 | 0.285532156 | 0.729631474 |
| 0.302385336 | -1.067908126 | 0.285561957 | 0.72964364 |
| 0.087540828 | 1.067884072 | 0.285572808 | 0.72964364 |
| 0.423429983 | -1.067707114 | 0.285652648 | 0.72980177 |
| 0.406079004 | -1.067629689 | 0.285687586 | 0.72984517 |
| 2.621479503 | -1.067521284 | 0.285736508 | 0.729924286 |
| 3.240554803 | -1.06744314 | 0.285771777 | 0.729968518 |
| 0.573820391 | 1.067354237 | 0.285811905 | 0.730025156 |
| 0.696857829 | 1.067266559 | 0.285851484 | 0.730080385 |
| 0.497214791 | 1.067156586 | 0.285901133 | 0.73014144 |
| 0.628910711 | 1.067134055 | 0.285911306 | 0.73014144 |
| 0.136504502 | 1.066974127 | 0.285983519 | 0.730279986 |
| 0.513668748 | -1.066795863 | 0.286064027 | 0.730370375 |
| 2.513851678 | 1.06674118 | 0.286088726 | 0.730370375 |
| 0.648899802 | -1.066726816 | 0.286095214 | 0.730370375 |
| 0.081733005 | 1.066724214 | 0.28609639 | 0.730370375 |
| 0.660706406 | -1.066685751 | 0.286113764 | 0.730370375 |
| 0.610306036 | 1.066657115 | 0.286126699 | 0.730370375 |

| | | | |
|---|---|---|---|
| 0.511156073 | 1.066510525 | 0.286192923 | 0.730493558 |
| 0.106842776 | 1.066359937 | 0.286260965 | 0.730621362 |
| 0.090894782 | -1.066317693 | 0.286280054 | 0.730624219 |
| 1.072060787 | -1.066070243 | 0.28639189 | 0.730841632 |
| 0.567596168 | 1.066044485 | 0.286403533 | 0.730841632 |
| 0.7570068 | -1.066009896 | 0.286419169 | 0.730841632 |
| 0.611615689 | 1.065953251 | 0.286444775 | 0.730861102 |
| 0.338236666 | -1.065780368 | 0.286522937 | 0.730935108 |
| 0.275246911 | 1.065769104 | 0.286528031 | 0.730935108 |
| 0.19306742 | -1.065732738 | 0.286544474 | 0.730935108 |
| 0.248169109 | 1.065653528 | 0.286580293 | 0.730935108 |
| 0.513638133 | -1.065653182 | 0.286580449 | 0.730935108 |
| 0.235124528 | 1.065650535 | 0.286581646 | 0.730935108 |
| 0.139677235 | 1.065525118 | 0.286638365 | 0.731005982 |
| 0.709002278 | 1.06550958 | 0.286645393 | 0.731005982 |
| 0.141960104 | -1.065435263 | 0.286679006 | 0.73104585 |
| 0.335914743 | 1.065339865 | 0.286722159 | 0.731110037 |
| 0.657002332 | -1.065235371 | 0.286769431 | 0.731160138 |
| 0.219728559 | 1.065216931 | 0.286777774 | 0.731160138 |
| 1.474225607 | -1.06484897 | 0.286944281 | 0.731538786 |
| 0.148695818 | -1.06478807 | 0.286971845 | 0.731563188 |
| 0.720672669 | 1.064481996 | 0.287110406 | 0.731870526 |
| 0.502637021 | 1.064411532 | 0.287142312 | 0.731892876 |
| 1.098282208 | -1.064369951 | 0.287161141 | 0.731892876 |
| 0.395564883 | 1.064327243 | 0.287180481 | 0.731892876 |
| 0.69987576 | -1.06430362 | 0.287191179 | 0.731892876 |
| 0.300394607 | 1.064212816 | 0.287232302 | 0.731951799 |
| 0.172153241 | 1.064081764 | 0.287291661 | 0.732024987 |
| 0.323114028 | 1.063903145 | 0.287372578 | 0.732024987 |
| 3.078214054 | -1.063890133 | 0.287378473 | 0.732024987 |
| 0.690417991 | 1.063869059 | 0.287388021 | 0.732024987 |
| 0.411445635 | -1.063847334 | 0.287397865 | 0.732024987 |
| 0.362842575 | -1.063838878 | 0.287401696 | 0.732024987 |
| 1.424355826 | -1.063830483 | 0.2874055 | 0.732024987 |
| 0.338877035 | -1.063809716 | 0.287414909 | 0.732024987 |
| 0.994380715 | 1.063756276 | 0.287439123 | 0.732024987 |
| 2.002550038 | -1.063751986 | 0.287441068 | 0.732024987 |
| 1.967114896 | 1.063670436 | 0.287478022 | 0.732048134 |
| 0.26152074 | -1.063652463 | 0.287486166 | 0.732048134 |
| 1.193714172 | -1.063543125 | 0.287535719 | 0.732116277 |
| 0.125819643 | 1.063465428 | 0.287570935 | 0.732116277 |
| 0.282400702 | -1.063435846 | 0.287584344 | 0.732116277 |
| 0.549316573 | -1.063431894 | 0.287586135 | 0.732116277 |
| 0.509561579 | 1.063394777 | 0.287602961 | 0.732116277 |
| 0.205929632 | 1.063325301 | 0.287634455 | 0.732150609 |

| | | | |
|---|---|---|---|
| 0.694370791 | 1.063236321 | 0.287674795 | 0.732200338 |
| 1.827956296 | -1.063202763 | 0.287690009 | 0.732200338 |
| 0.126524556 | -1.063123332 | 0.287726025 | 0.732246164 |
| 0.244087098 | -1.062981505 | 0.287790339 | 0.732363998 |
| 2.518053205 | -1.06291161 | 0.287822037 | 0.732398823 |
| 0.73974538 | -1.062794359 | 0.287875218 | 0.732488305 |
| 0.801470828 | -1.062710001 | 0.287913484 | 0.732539827 |
| 0.116493345 | 1.062656895 | 0.287937575 | 0.73255528 |
| 1.519406511 | 1.062541676 | 0.287989849 | 0.732600875 |
| 0.556065128 | 1.062532259 | 0.287994121 | 0.732600875 |
| 0.422113381 | 1.062480199 | 0.288017743 | 0.732600875 |
| 1.64322073 | -1.062458538 | 0.288027571 | 0.732600875 |
| 0.388094765 | -1.062328629 | 0.288086522 | 0.732704979 |
| 0.313116119 | -1.062214722 | 0.288138218 | 0.732790622 |
| 0.396884221 | -1.062114288 | 0.288183804 | 0.732860715 |
| 0.191890284 | 1.062048368 | 0.288213728 | 0.73287591 |
| 0.19351137 | 1.062021709 | 0.28822583 | 0.73287591 |
| 0.351387999 | 1.061670025 | 0.288385512 | 0.733203429 |
| 1.598377047 | 1.061658592 | 0.288390704 | 0.733203429 |
| 0.154418599 | 1.06161413 | 0.288410897 | 0.733208918 |
| 0.75220892 | -1.061207257 | 0.288595722 | 0.733632917 |
| 0.458168696 | -1.061157025 | 0.288618546 | 0.733645067 |
| 0.735492831 | 1.061059512 | 0.288662856 | 0.733673544 |
| 0.739311008 | -1.061052949 | 0.288665839 | 0.733673544 |
| 0.596334087 | -1.060991723 | 0.288693663 | 0.733691372 |
| 0.201956884 | 1.060935893 | 0.288719036 | 0.733691372 |
| 0.846042761 | 1.060918393 | 0.28872699 | 0.733691372 |
| 1.578233691 | -1.06073876 | 0.28880864 | 0.733779776 |
| 1.094307622 | -1.060723895 | 0.288815398 | 0.733779776 |
| 0.613179133 | 1.060684717 | 0.288833208 | 0.733779776 |
| 1.975731758 | 1.060683041 | 0.28883397 | 0.733779776 |
| 0.344164884 | 1.060626585 | 0.288859636 | 0.73379913 |
| 0.364483151 | 1.060494439 | 0.288919718 | 0.733905905 |
| 0.278213911 | -1.060452679 | 0.288938707 | 0.733908288 |
| 0.350263631 | -1.060339363 | 0.288990237 | 0.73399332 |
| 0.313294002 | -1.060211204 | 0.289048525 | 0.734039994 |
| 0.285385669 | 1.060205261 | 0.289051228 | 0.734039994 |
| 0.371588492 | -1.060179872 | 0.289062776 | 0.734039994 |
| 1.109841911 | 1.05996645 | 0.289159863 | 0.734186345 |
| 1.017819013 | -1.059962208 | 0.289161793 | 0.734186345 |
| 1.05566096 | -1.059895892 | 0.289191965 | 0.734186345 |
| 0.772807184 | -1.05989441 | 0.289192639 | 0.734186345 |
| 2.54353957 | 1.059773115 | 0.289247831 | 0.734235889 |
| 0.463712555 | -1.059772145 | 0.289248272 | 0.734235889 |
| 0.186260613 | -1.059533952 | 0.289356675 | 0.734465208 |

| | | | |
|---|---|---|---|
| 2.477573776 | 1.059356405 | 0.289437496 | 0.734615386 |
| 3.181894656 | -1.059311679 | 0.289457858 | 0.734615386 |
| 0.14859085 | -1.05928491 | 0.289470045 | 0.734615386 |
| 1.535696785 | -1.059236801 | 0.289491949 | 0.734625119 |
| 0.370750765 | 1.059183175 | 0.289516366 | 0.734641229 |
| 1.166358242 | -1.059049621 | 0.289577182 | 0.734749692 |
| 0.214236272 | 1.058547603 | 0.28980586 | 0.735243387 |
| 0.485589954 | -1.05853485 | 0.289811671 | 0.735243387 |
| 0.514843649 | -1.05850339 | 0.289826006 | 0.735243387 |
| 1.524901484 | -1.058354385 | 0.289893907 | 0.735369758 |
| 0.441308109 | -1.058214503 | 0.289957661 | 0.73546737 |
| 2.480492335 | 1.058175363 | 0.289975501 | 0.73546737 |
| 0.547436299 | 1.058150894 | 0.289986655 | 0.73546737 |
| 0.201804691 | -1.058065656 | 0.290025511 | 0.735480701 |
| 0.105577563 | -1.057982918 | 0.29006323 | 0.735480701 |
| 0.326815594 | -1.057905907 | 0.290098342 | 0.735480701 |
| 0.25567439 | -1.057860181 | 0.290119191 | 0.735480701 |
| 0.337883458 | 1.057844206 | 0.290126475 | 0.735480701 |
| 0.67028708 | -1.057835045 | 0.290130652 | 0.735480701 |
| 2.499438475 | -1.05783018 | 0.290132871 | 0.735480701 |
| 0.169900339 | -1.057821944 | 0.290136626 | 0.735480701 |
| 0.428701155 | -1.05775217 | 0.290168444 | 0.735515498 |
| 0.153648241 | -1.057614487 | 0.290231235 | 0.735574786 |
| 0.363587959 | -1.057579295 | 0.290247286 | 0.735574786 |
| 0.433126926 | -1.057548893 | 0.290261153 | 0.735574786 |
| 0.466857422 | -1.057542211 | 0.290264201 | 0.735574786 |
| 1.321025278 | 1.057223282 | 0.290409697 | 0.735897628 |
| 1.939266261 | 1.057082969 | 0.290473723 | 0.736013999 |
| 1.123763027 | 1.057035187 | 0.290495529 | 0.736023382 |
| 0.693293861 | -1.05696005 | 0.29052982 | 0.736064397 |
| 0.402840504 | 1.056917712 | 0.290549144 | 0.736067488 |
| 0.218232346 | 1.056792778 | 0.290606171 | 0.736125621 |
| 0.065581617 | 1.05678811 | 0.290608302 | 0.736125621 |
| 0.192607961 | 1.056673435 | 0.290660653 | 0.736199775 |
| 0.108629285 | -1.056644659 | 0.290673791 | 0.736199775 |
| 0.240922157 | 1.056590102 | 0.2906987 | 0.736217001 |
| 0.666817773 | 1.056514411 | 0.29073326 | 0.736258667 |
| 0.552879777 | -1.05635861 | 0.290804408 | 0.736392976 |
| 0.384899334 | -1.056241842 | 0.290857739 | 0.736444461 |
| 2.090706418 | -1.056202602 | 0.290875662 | 0.736444461 |
| 0.597984337 | -1.056195122 | 0.290879079 | 0.736444461 |
| 0.152434827 | -1.056116688 | 0.290914907 | 0.736489308 |
| 0.219968748 | -1.055993494 | 0.290971187 | 0.736533819 |
| 0.422240248 | -1.055971855 | 0.290981074 | 0.736533819 |
| 0.307697192 | -1.055939116 | 0.290996032 | 0.736533819 |

| | | | |
|---|---|---|---|
| 1.091822763 | -1.055919596 | 0.29100495 | 0.736533819 |
| 2.074717381 | 1.055528384 | 0.291183735 | 0.736940448 |
| 0.375376613 | -1.055461585 | 0.29121427 | 0.736971852 |
| 0.333070736 | -1.055412153 | 0.291236867 | 0.736983167 |
| 1.097290023 | 1.055317779 | 0.291280013 | 0.737031882 |
| 0.516572678 | 1.055290744 | 0.291292373 | 0.737031882 |
| 0.283106355 | 1.055144466 | 0.291359258 | 0.737118697 |
| 0.603193437 | -1.055068993 | 0.291393772 | 0.737118697 |
| 2.501272247 | -1.05500434 | 0.29142334 | 0.737118697 |
| 1.049996796 | -1.054920014 | 0.291461908 | 0.737118697 |
| 0.271611437 | 1.054895705 | 0.291473027 | 0.737118697 |
| 2.521315607 | -1.054891312 | 0.291475036 | 0.737118697 |
| 0.211221509 | -1.054888722 | 0.291476221 | 0.737118697 |
| 0.412391923 | 1.054836821 | 0.291499961 | 0.737118697 |
| 0.219195892 | 1.054831466 | 0.291502411 | 0.737118697 |
| 0.110575243 | 1.054811886 | 0.291511367 | 0.737118697 |
| 0.314849008 | -1.054777744 | 0.291526986 | 0.737118697 |
| 1.96329652 | -1.054740024 | 0.291544242 | 0.737118697 |
| 0.154335688 | -1.054632997 | 0.291593207 | 0.737142134 |
| 0.336251285 | -1.054604623 | 0.291606189 | 0.737142134 |
| 2.486919466 | 1.054600878 | 0.291607902 | 0.737142134 |
| 0.104699276 | -1.054548389 | 0.291631919 | 0.737157013 |
| 1.558597366 | -1.054480117 | 0.291663159 | 0.737190147 |
| 0.176651677 | 1.054378995 | 0.291709435 | 0.73726128 |
| 0.168401673 | -1.054261561 | 0.291763182 | 0.737351284 |
| 0.283969226 | -1.054185638 | 0.291797934 | 0.737393275 |
| 0.081612824 | -1.05402717 | 0.291870478 | 0.737530758 |
| 0.180372195 | 1.053899133 | 0.2919291 | 0.737555871 |
| 0.116439338 | 1.053890608 | 0.291933003 | 0.737555871 |
| 0.116180439 | 1.053886602 | 0.291934838 | 0.737555871 |
| 0.077637344 | 1.053452834 | 0.2921335 | 0.737971005 |
| 0.61656459 | -1.053448567 | 0.292135455 | 0.737971005 |
| 0.386800416 | 1.053262178 | 0.292220848 | 0.738109009 |
| 0.159295064 | 1.053215605 | 0.292242188 | 0.738109009 |
| 0.141237814 | -1.053128271 | 0.292282207 | 0.738109009 |
| 1.04645256 | -1.053071115 | 0.2923084 | 0.738109009 |
| 0.27392837 | 1.053066468 | 0.29231053 | 0.738109009 |
| 0.079604718 | -1.052910134 | 0.292382181 | 0.738109009 |
| 0.257741143 | 1.052900795 | 0.292386462 | 0.738109009 |
| 0.607808315 | 1.05287075 | 0.292400233 | 0.738109009 |
| 0.250397936 | -1.052858255 | 0.292405961 | 0.738109009 |
| 0.313409832 | -1.052852759 | 0.29240848 | 0.738109009 |
| 0.264696271 | -1.052813299 | 0.292426569 | 0.738109009 |
| 2.573717123 | -1.052809981 | 0.292428089 | 0.738109009 |
| 2.487275263 | 1.052789009 | 0.292437703 | 0.738109009 |

| | | | |
|---|---|---|---|
| 0.287034286 | -1.052753884 | 0.292453806 | 0.738109009 |
| 0.175808856 | -1.052735144 | 0.292462397 | 0.738109009 |
| 0.171477755 | 1.052654115 | 0.292499546 | 0.738156944 |
| 0.101205037 | -1.052605504 | 0.292521833 | 0.738167372 |
| 3.205498566 | -1.052513684 | 0.292563936 | 0.738193481 |
| 0.4727369 | -1.052479384 | 0.292579664 | 0.738193481 |
| 0.691281928 | 1.05246313 | 0.292587118 | 0.738193481 |
| 3.256396538 | -1.052416901 | 0.292608318 | 0.738193481 |
| 0.286892566 | 1.052379606 | 0.292625421 | 0.738193481 |
| 0.182755076 | -1.052345384 | 0.292641117 | 0.738193481 |
| 0.425481811 | 1.052228631 | 0.292694667 | 0.738282757 |
| 0.266768566 | -1.052069846 | 0.292767506 | 0.738420673 |
| 0.595657348 | -1.051991412 | 0.29280349 | 0.738430668 |
| 0.225053064 | -1.05197613 | 0.292810501 | 0.738430668 |
| 0.115643308 | 1.05194245 | 0.292825954 | 0.738430668 |
| 2.48525493 | 1.051812537 | 0.292885566 | 0.738507415 |
| 1.238443249 | -1.051789272 | 0.292896242 | 0.738507415 |
| 0.209860893 | 1.051752788 | 0.292912985 | 0.738507415 |
| 0.625676887 | 1.051713577 | 0.29293098 | 0.738507415 |
| 0.754473457 | -1.051678217 | 0.292947208 | 0.738507415 |
| 0.552234137 | -1.051405859 | 0.293072226 | 0.738774712 |
| 0.126490625 | -1.051336328 | 0.293104148 | 0.738774712 |
| 0.883264581 | -1.051291323 | 0.293124811 | 0.738774712 |
| 1.602014276 | 1.051257331 | 0.293140419 | 0.738774712 |
| 0.177139465 | -1.051243121 | 0.293146943 | 0.738774712 |
| 0.194021532 | -1.051209762 | 0.293162261 | 0.738774712 |
| 0.118141733 | 1.051168294 | 0.293181302 | 0.738776907 |
| 0.809201254 | 1.051044448 | 0.293238176 | 0.738846336 |
| 0.143449224 | -1.050988515 | 0.293263865 | 0.738846336 |
| 0.49903435 | -1.050981244 | 0.293267204 | 0.738846336 |
| 3.207708807 | 1.050874624 | 0.293316176 | 0.738846336 |
| 0.412522983 | -1.050856948 | 0.293324296 | 0.738846336 |
| 1.989024327 | 1.050814542 | 0.293343775 | 0.738846336 |
| 0.992961129 | 1.050731151 | 0.293382085 | 0.738846336 |
| 1.073487959 | -1.050728652 | 0.293383233 | 0.738846336 |
| 1.571031017 | -1.050657409 | 0.293415964 | 0.738846336 |
| 0.75618838 | 1.050652554 | 0.293418195 | 0.738846336 |
| 0.129057444 | -1.050606193 | 0.293439496 | 0.738846336 |
| 1.964095507 | -1.05059278 | 0.293445658 | 0.738846336 |
| 0.512159845 | -1.050550912 | 0.293464896 | 0.738846336 |
| 1.123736392 | -1.050533119 | 0.293473072 | 0.738846336 |
| 0.907763975 | 1.050474102 | 0.293500192 | 0.738846336 |
| 2.507090075 | -1.050453539 | 0.293509641 | 0.738846336 |
| 0.697228032 | -1.050407938 | 0.293530597 | 0.738846336 |
| 0.118892578 | -1.050386893 | 0.293540269 | 0.738846336 |

| | | | |
|---|---|---|---|
| 1.985029095 | 1.050356739 | 0.293554127 | 0.738846336 |
| 0.306736554 | -1.050316642 | 0.293572556 | 0.738846981 |
| 0.456848887 | 1.050110967 | 0.293667097 | 0.738870501 |
| 0.144853347 | -1.050107492 | 0.293668694 | 0.738870501 |
| 0.143264581 | -1.050013056 | 0.29371211 | 0.738870501 |
| 0.266391343 | 1.050010108 | 0.293713466 | 0.738870501 |
| 0.239524362 | -1.049949538 | 0.293741314 | 0.738870501 |
| 0.399446947 | 1.049938188 | 0.293746533 | 0.738870501 |
| 0.191490561 | -1.049866603 | 0.293779448 | 0.738870501 |
| 0.141392924 | 1.049851068 | 0.293786592 | 0.738870501 |
| 0.298222493 | -1.049809165 | 0.293805861 | 0.738870501 |
| 0.39952471 | -1.049797789 | 0.293811092 | 0.738870501 |
| 1.174659202 | 1.049764353 | 0.293826468 | 0.738870501 |
| 0.181787274 | 1.049744206 | 0.293835734 | 0.738870501 |
| 1.234037419 | -1.049730836 | 0.293841882 | 0.738870501 |
| 0.952935626 | 1.049719878 | 0.293846922 | 0.738870501 |
| 0.296880452 | -1.049596198 | 0.293903806 | 0.738870501 |
| 0.117567743 | 1.049586967 | 0.293908052 | 0.738870501 |
| 0.222013188 | 1.049571046 | 0.293915375 | 0.738870501 |
| 0.810881076 | 1.049570517 | 0.293915618 | 0.738870501 |
| 0.284610036 | -1.049545371 | 0.293927185 | 0.738870501 |
| 0.821044115 | -1.049376752 | 0.294004753 | 0.738967728 |
| 0.316377302 | 1.049354237 | 0.294015112 | 0.738967728 |
| 0.862691701 | 1.04934277 | 0.294020388 | 0.738967728 |
| 0.193774972 | 1.048991347 | 0.294182101 | 0.73919449 |
| 0.399746005 | 1.048942236 | 0.294204705 | 0.73919449 |
| 0.704938143 | -1.048902451 | 0.294223017 | 0.73919449 |
| 0.223608552 | -1.04886213 | 0.294241577 | 0.73919449 |
| 0.237687611 | -1.048841863 | 0.294250907 | 0.73919449 |
| 0.606245332 | 1.048803482 | 0.294268575 | 0.73919449 |
| 0.268861796 | -1.048798978 | 0.294270648 | 0.73919449 |
| 2.394352223 | 1.048792002 | 0.294273859 | 0.73919449 |
| 0.187664446 | -1.048791177 | 0.294274239 | 0.73919449 |
| 0.751267864 | -1.048600705 | 0.294361931 | 0.739369087 |
| 0.191483144 | -1.048497372 | 0.294409512 | 0.739441427 |
| 0.544795947 | -1.048459167 | 0.294427106 | 0.739441427 |
| 0.115342137 | 1.04838993 | 0.294458991 | 0.739468622 |
| 0.063256675 | 1.048336479 | 0.294483608 | 0.739468622 |
| 0.213760886 | -1.04831718 | 0.294492497 | 0.739468622 |
| 0.884231025 | 1.048186521 | 0.294552679 | 0.739515135 |
| 0.216570382 | -1.048154976 | 0.294567211 | 0.739515135 |
| 1.521015328 | -1.048092796 | 0.294595855 | 0.739515135 |
| 2.073265261 | -1.048091001 | 0.294596682 | 0.739515135 |
| 0.118228613 | -1.048079536 | 0.294601964 | 0.739515135 |
| 0.39652397 | 1.04796069 | 0.294656718 | 0.739580381 |

| | | | |
|---|---|---|---|
| 0.140655567 | 1.047938145 | 0.294667106 | 0.739580381 |
| 1.140078034 | -1.047904678 | 0.294682527 | 0.739580381 |
| 0.291587425 | -1.047864494 | 0.294701043 | 0.739581199 |
| 0.10143358 | 1.047727647 | 0.294764106 | 0.739691468 |
| 0.372143808 | -1.047690192 | 0.294781368 | 0.739691468 |
| 3.227915185 | 1.047639907 | 0.294804544 | 0.739703971 |
| 1.061987199 | 1.04753884 | 0.294851128 | 0.739774539 |
| 3.275627396 | 1.047499943 | 0.294869058 | 0.739774539 |
| 0.193296421 | -1.047368434 | 0.294929684 | 0.739867942 |
| 0.836134089 | 1.047340241 | 0.294942683 | 0.739867942 |
| 0.171735338 | 1.04728319 | 0.294968987 | 0.739888276 |
| 0.258021231 | -1.047134215 | 0.295037681 | 0.740014931 |
| 0.099404909 | 1.047090828 | 0.295057689 | 0.740019464 |
| 0.61938197 | -1.046841793 | 0.295172551 | 0.740261879 |
| 0.204195434 | -1.046712961 | 0.295231984 | 0.740361838 |
| 0.418692788 | 1.046676452 | 0.295248828 | 0.740361838 |
| 0.168251626 | -1.046600036 | 0.295284085 | 0.740404584 |
| 0.519376038 | -1.046416637 | 0.295368715 | 0.740571115 |
| 0.564674094 | -1.046303207 | 0.295421065 | 0.740616788 |
| 0.388807438 | -1.046280631 | 0.295431485 | 0.740616788 |
| 2.079401584 | -1.046254899 | 0.295443362 | 0.740616788 |
| 0.972363032 | 1.046199885 | 0.295468756 | 0.740616788 |
| 0.218903071 | 1.046162748 | 0.295485899 | 0.740616788 |
| 1.612837505 | 1.046140377 | 0.295496226 | 0.740616788 |
| 0.816961365 | 1.046042183 | 0.295541557 | 0.740684745 |
| 0.242214557 | -1.045847071 | 0.295631645 | 0.740864855 |
| 0.332678833 | 1.045699919 | 0.2956996 | 0.740989483 |
| 0.405792201 | -1.045600943 | 0.295745314 | 0.74103731 |
| 0.845423714 | 1.045579672 | 0.295755139 | 0.74103731 |
| 2.515124091 | 1.04546649 | 0.29580742 | 0.741122634 |
| 0.327579582 | -1.045349651 | 0.295861398 | 0.741191057 |
| 0.283606225 | 1.045325196 | 0.295872697 | 0.741191057 |
| 0.195451313 | 1.045289 | 0.29588942 | 0.741191057 |
| 1.506205014 | -1.045213823 | 0.295924156 | 0.741193772 |
| 0.11873771 | -1.045171586 | 0.295943673 | 0.741193772 |
| 0.274289479 | -1.045168295 | 0.295945194 | 0.741193772 |
| 0.800513704 | 1.04502333 | 0.296012187 | 0.741315891 |
| 0.25903145 | -1.044940868 | 0.2960503 | 0.741362387 |
| 0.181545293 | 1.044904259 | 0.296067221 | 0.741362387 |
| 1.068921223 | -1.044813108 | 0.296109355 | 0.74142223 |
| 0.32461906 | -1.044675704 | 0.296172878 | 0.741457847 |
| 0.621854767 | -1.044656125 | 0.29618193 | 0.741457847 |
| 0.569163701 | -1.044649789 | 0.296184859 | 0.741457847 |
| 0.281805628 | -1.044624556 | 0.296196526 | 0.741457847 |
| 0.324992676 | -1.044561235 | 0.296225804 | 0.741485485 |

| | | | |
|---|---|---|---|
| 0.650466747 | 1.044407195 | 0.296297036 | 0.741618129 |
| 0.074522811 | 1.044325843 | 0.29633466 | 0.741666644 |
| 0.31048589 | 1.044173702 | 0.296405031 | 0.741791426 |
| 0.414713845 | 1.044139168 | 0.296421007 | 0.741791426 |
| 0.135781551 | -1.043989221 | 0.296490377 | 0.741840565 |
| 0.129016547 | -1.043975086 | 0.296496917 | 0.741840565 |
| 0.122870834 | 1.043964653 | 0.296501744 | 0.741840565 |
| 3.257698232 | 1.043909309 | 0.296527351 | 0.741840565 |
| 0.63766392 | 1.043899537 | 0.296531872 | 0.741840565 |
| 1.007726715 | 1.043836265 | 0.29656115 | 0.741868162 |
| 0.781577712 | 1.043689317 | 0.296629154 | 0.741992626 |
| 0.772007412 | -1.043602463 | 0.296669353 | 0.742047527 |
| 0.272492596 | -1.043474253 | 0.296728699 | 0.742118703 |
| 0.10441454 | -1.04345146 | 0.296739251 | 0.742118703 |
| 0.386038615 | -1.043366286 | 0.296778682 | 0.742118703 |
| 0.197526525 | -1.043292532 | 0.296812829 | 0.742118703 |
| 2.018425425 | -1.04328326 | 0.296817122 | 0.742118703 |
| 0.238187583 | -1.043243687 | 0.296835445 | 0.742118703 |
| 0.248666143 | 1.043232729 | 0.296840519 | 0.742118703 |
| 0.850081787 | -1.04320621 | 0.296852798 | 0.742118703 |
| 0.895707008 | 1.043186157 | 0.296862084 | 0.742118703 |
| 0.048903795 | 1.043127293 | 0.296889342 | 0.742141214 |
| 1.967410372 | -1.042926851 | 0.296982173 | 0.742327627 |
| 2.525331607 | 1.042752003 | 0.297063166 | 0.742484429 |
| 1.147244636 | 1.042685366 | 0.297094038 | 0.742503326 |
| 0.146821011 | -1.042609588 | 0.297129147 | 0.742503326 |
| 0.483769444 | -1.042606408 | 0.29713062 | 0.742503326 |
| 0.240733204 | 1.042578016 | 0.297143775 | 0.742503326 |
| 1.641424478 | 1.04245159 | 0.297202359 | 0.742554499 |
| 0.423392181 | -1.042423353 | 0.297215444 | 0.742554499 |
| 0.967324906 | -1.042415584 | 0.297219045 | 0.742554499 |
| 2.115995829 | 1.042296417 | 0.297274273 | 0.742643271 |
| 0.157256649 | -1.042260094 | 0.297291108 | 0.742643271 |
| 0.232229419 | 1.042201868 | 0.297318097 | 0.742665061 |
| 2.510543846 | -1.042160136 | 0.297337442 | 0.742667755 |
| 1.517255319 | 1.042104062 | 0.297363436 | 0.742687055 |
| 0.499417108 | 1.04189156 | 0.297461957 | 0.742850753 |
| 0.543591536 | 1.041883877 | 0.29746552 | 0.742850753 |
| 0.177724312 | -1.041775577 | 0.29751574 | 0.742893445 |
| 0.576112669 | 1.041768204 | 0.297519159 | 0.742893445 |
| 0.260145965 | -1.041705907 | 0.297548049 | 0.742919958 |
| 0.301899139 | -1.041624422 | 0.297585842 | 0.742968692 |
| 1.618199026 | -1.041503566 | 0.297641899 | 0.743012818 |
| 0.542673526 | -1.041497791 | 0.297644578 | 0.743012818 |
| 0.100820656 | 1.041468124 | 0.29765834 | 0.743012818 |

| | | | |
|---|---|---|---|
| 0.206349292 | 1.041317652 | 0.297728147 | 0.743094813 |
| 1.486171298 | 1.041290702 | 0.297740651 | 0.743094813 |
| 1.144235796 | -1.041279134 | 0.297746018 | 0.743094813 |
| 0.289591623 | 1.041202753 | 0.297781458 | 0.743137646 |
| 0.230851112 | -1.041154136 | 0.297804018 | 0.743148331 |
| 3.199028064 | -1.041091096 | 0.297833272 | 0.743175718 |
| 1.109110374 | 1.041035876 | 0.297858898 | 0.743194052 |
| 0.384642555 | -1.040921859 | 0.297911816 | 0.743216365 |
| 1.078208753 | -1.040891937 | 0.297925704 | 0.743216365 |
| 0.197568308 | -1.040884857 | 0.297928991 | 0.743216365 |
| 3.181261934 | -1.040821991 | 0.297958172 | 0.743216365 |
| 0.200517961 | 1.040819692 | 0.297959239 | 0.743216365 |
| 0.47382622 | 1.040606867 | 0.298058043 | 0.743402112 |
| 1.534669407 | 1.040580523 | 0.298070275 | 0.743402112 |
| 0.373865656 | -1.040443894 | 0.298133718 | 0.743514733 |
| 0.238650625 | -1.040262667 | 0.298217884 | 0.743679019 |
| 0.391156439 | 1.040141086 | 0.298274358 | 0.743741296 |
| 0.458201166 | -1.040119294 | 0.298284481 | 0.743741296 |
| 0.248814995 | 1.04005871 | 0.298312625 | 0.743741296 |
| 1.047585816 | 1.040051385 | 0.298316028 | 0.743741296 |
| 0.353593144 | -1.039954869 | 0.298360869 | 0.743807481 |
| 0.620943201 | -1.039879199 | 0.298396028 | 0.743809532 |
| 0.468032718 | 1.039874351 | 0.29839828 | 0.743809532 |
| 0.131563147 | 1.039600321 | 0.298525628 | 0.744081349 |
| 0.230522729 | 1.039477379 | 0.298582773 | 0.744178165 |
| 0.298100129 | 1.03943032 | 0.298604649 | 0.744187067 |
| 1.092484183 | 1.039386135 | 0.29862519 | 0.744192642 |
| 0.130827387 | -1.039281509 | 0.298673832 | 0.744213212 |
| 0.17780733 | -1.03926864 | 0.298679815 | 0.744213212 |
| 0.630328908 | -1.039222073 | 0.298701467 | 0.744213212 |
| 0.120665001 | -1.039210903 | 0.298706661 | 0.744213212 |
| 0.762666511 | -1.039087212 | 0.298764178 | 0.744310904 |
| 0.245402972 | 1.038957162 | 0.29882466 | 0.744415968 |
| 0.168012278 | -1.038769131 | 0.298912121 | 0.744544741 |
| 1.044402754 | 1.038730308 | 0.298930181 | 0.744544741 |
| 0.276277235 | -1.038727927 | 0.298931289 | 0.744544741 |
| 1.051105555 | 1.038298118 | 0.299131285 | 0.744997229 |
| 0.582767997 | 1.038255479 | 0.29915113 | 0.745000427 |
| 1.616672938 | -1.038216622 | 0.299169216 | 0.745000427 |
| 1.052661409 | 1.038025193 | 0.299258326 | 0.745176692 |
| 0.988580652 | 1.03785461 | 0.299337748 | 0.745307341 |
| 0.578539965 | -1.037833761 | 0.299347456 | 0.745307341 |
| 0.234063731 | -1.037719493 | 0.299400667 | 0.745351511 |
| 0.168409939 | 1.037716929 | 0.299401861 | 0.745351511 |
| 0.117461122 | 1.037588069 | 0.299461875 | 0.745455268 |

| | | | |
| --- | --- | --- | --- |
| 0.326119855 | 1.037545193 | 0.299481845 | 0.74545934 |
| 0.161747127 | -1.037464085 | 0.299519625 | 0.745507739 |
| 0.721562063 | 1.037414838 | 0.299542566 | 0.7455192 |
| 0.137951956 | 1.037368259 | 0.299564265 | 0.745527569 |
| 1.574159549 | -1.037220613 | 0.299633053 | 0.745602249 |
| 0.42230874 | 1.037167908 | 0.299657611 | 0.745602249 |
| 0.091807638 | 1.037165965 | 0.299658517 | 0.745602249 |
| 0.414226952 | 1.037098566 | 0.299689923 | 0.745602249 |
| 0.486153951 | -1.037091904 | 0.299693028 | 0.745602249 |
| 0.456952477 | -1.037066431 | 0.299704899 | 0.745602249 |
| 0.377566044 | -1.037028357 | 0.299722642 | 0.745602249 |
| 0.149237441 | 1.03695661 | 0.299756079 | 0.745639809 |
| 1.00715128 | 1.03685302 | 0.299804362 | 0.745680998 |
| 0.210102388 | 1.036842385 | 0.299809319 | 0.745680998 |
| 0.253189191 | -1.036783988 | 0.29983654 | 0.745685183 |
| 0.118892417 | -1.036760085 | 0.299847682 | 0.745685183 |
| 0.150698933 | 1.036565749 | 0.299938283 | 0.745790198 |
| 1.082299376 | -1.036564396 | 0.299938914 | 0.745790198 |
| 1.145933603 | 1.036551411 | 0.299944968 | 0.745790198 |
| 0.678717582 | -1.036512134 | 0.299963282 | 0.745790198 |
| 0.17656653 | 1.036266985 | 0.300077604 | 0.746000906 |
| 0.096731127 | -1.036226688 | 0.300096399 | 0.746000906 |
| 1.076489685 | -1.036189002 | 0.300113977 | 0.746000906 |
| 0.817539062 | -1.036173038 | 0.300121423 | 0.746000906 |
| 0.12141405 | 1.036055921 | 0.300176054 | 0.74605304 |
| 1.207336908 | -1.036027596 | 0.300189269 | 0.74605304 |
| 0.222213838 | -1.036010069 | 0.300197445 | 0.74605304 |
| 2.546526282 | -1.035962529 | 0.300219624 | 0.746062556 |
| 0.089822151 | 1.035697084 | 0.300343483 | 0.746259138 |
| 1.917458977 | 1.03567697 | 0.30035287 | 0.746259138 |
| 0.263825434 | -1.035638569 | 0.300370792 | 0.746259138 |
| 0.212364429 | -1.035625515 | 0.300376884 | 0.746259138 |
| 0.129152888 | 1.035596335 | 0.300390502 | 0.746259138 |
| 0.316666738 | 1.03545795 | 0.300455094 | 0.746346814 |
| 0.792152694 | -1.035356996 | 0.300502221 | 0.746346814 |
| 0.326486179 | -1.035264503 | 0.300545403 | 0.746346814 |
| 0.518769152 | -1.035211302 | 0.300570242 | 0.746346814 |
| 0.482246435 | 1.035202145 | 0.300574517 | 0.746346814 |
| 0.19056019 | 1.035126869 | 0.300609666 | 0.746346814 |
| 0.269467836 | 1.035109055 | 0.300617984 | 0.746346814 |
| 0.391505292 | -1.03510825 | 0.30061836 | 0.746346814 |
| 0.146212343 | -1.035002331 | 0.300667823 | 0.746346814 |
| 0.66684618 | 1.034950304 | 0.30069212 | 0.746346814 |
| 0.385873461 | 1.034911955 | 0.300710031 | 0.746346814 |
| 0.546348999 | -1.03489037 | 0.300720112 | 0.746346814 |

| | | | |
| --- | --- | --- | --- |
| 0.281678518 | -1.034881786 | 0.300724122 | 0.746346814 |
| 0.587864908 | -1.03485286 | 0.300737632 | 0.746346814 |
| 2.540150415 | -1.03479817 | 0.300763178 | 0.746346814 |
| 0.387911495 | -1.034787203 | 0.3007683 | 0.746346814 |
| 0.271187985 | 1.034768039 | 0.300777252 | 0.746346814 |
| 0.591959424 | -1.034745669 | 0.300787702 | 0.746346814 |
| 0.228947858 | -1.034731176 | 0.300794472 | 0.746346814 |
| 0.515535388 | 1.034698463 | 0.300809754 | 0.746346814 |
| 0.299852812 | -1.034695185 | 0.300811285 | 0.746346814 |
| 0.353152758 | -1.034565464 | 0.30087189 | 0.746451628 |
| 0.540752251 | 1.034397038 | 0.300950588 | 0.746574978 |
| 0.127885346 | 1.034380466 | 0.300958333 | 0.746574978 |
| 0.225847918 | -1.034226768 | 0.301030163 | 0.746707606 |
| 0.230588593 | -1.034047311 | 0.301114046 | 0.746870113 |
| 0.547577288 | -1.033739379 | 0.301258018 | 0.747065303 |
| 2.523657659 | -1.033719327 | 0.301267395 | 0.747065303 |
| 1.090628966 | 1.033713188 | 0.301270266 | 0.747065303 |
| 1.432481062 | 1.033685565 | 0.301283184 | 0.747065303 |
| 0.595329652 | 1.033682509 | 0.301284613 | 0.747065303 |
| 2.51277612 | -1.033602639 | 0.301321965 | 0.747112359 |
| 0.435619887 | -1.033443119 | 0.301396577 | 0.747172647 |
| 0.146577617 | 1.033432912 | 0.301401351 | 0.747172647 |
| 0.257575985 | -1.033432783 | 0.301401411 | 0.747172647 |
| 0.496732911 | 1.033321026 | 0.301453691 | 0.747213385 |
| 0.455093266 | 1.033293874 | 0.301466393 | 0.747213385 |
| 0.113323622 | 1.033245986 | 0.301488797 | 0.747213385 |
| 0.690571623 | 1.033240516 | 0.301491357 | 0.747213385 |
| 0.237161183 | -1.033155688 | 0.301531046 | 0.7472662 |
| 0.141411771 | -1.03291899 | 0.301641811 | 0.747489408 |
| 0.192707086 | 1.032857952 | 0.301670379 | 0.747489408 |
| 0.278844767 | 1.03284537 | 0.301676268 | 0.747489408 |
| 1.546457959 | -1.032734569 | 0.301728131 | 0.747536324 |
| 0.434549496 | -1.03272636 | 0.301731974 | 0.747536324 |
| 3.258809593 | 1.032667668 | 0.301759449 | 0.747558261 |
| 0.149731282 | -1.032628892 | 0.301777602 | 0.747558261 |
| 0.406790742 | -1.032534307 | 0.301821885 | 0.747622407 |
| 0.31249267 | 1.032454965 | 0.301859034 | 0.747668877 |
| 0.221884976 | -1.032311039 | 0.301926432 | 0.747790257 |
| 0.505500263 | -1.032228423 | 0.301965123 | 0.747792533 |
| 1.486215869 | -1.032207918 | 0.301974726 | 0.747792533 |
| 1.599658981 | -1.032191263 | 0.301982527 | 0.747792533 |
| 1.549564606 | -1.032075074 | 0.30203695 | 0.747881748 |
| 0.453165928 | 1.032006352 | 0.302069142 | 0.747913217 |
| 0.206890733 | 1.031969408 | 0.302086449 | 0.747913217 |
| 0.771176612 | -1.031805066 | 0.302163446 | 0.748058295 |

| | | | |
|---|---|---|---|
| 0.121316573 | -1.031655203 | 0.30223367 | 0.748109812 |
| 0.258767601 | 1.031614293 | 0.302252842 | 0.748109812 |
| 0.360424259 | 1.031573196 | 0.302272103 | 0.748109812 |
| 0.164788875 | 1.031564756 | 0.302276058 | 0.748109812 |
| 0.436560405 | -1.031534067 | 0.302290441 | 0.748109812 |
| 0.079545624 | 1.031525075 | 0.302294656 | 0.748109812 |
| 1.538238529 | -1.031391341 | 0.30235734 | 0.748174485 |
| 0.112031395 | -1.031390804 | 0.302357592 | 0.748174485 |
| 1.067726807 | 1.031221073 | 0.302437161 | 0.748309915 |
| 0.39550094 | 1.031176634 | 0.302457996 | 0.748309915 |
| 1.552874324 | 1.031156283 | 0.302467538 | 0.748309915 |
| 0.144567808 | 1.031010947 | 0.302535686 | 0.748432974 |
| 1.997822135 | -1.030971656 | 0.302554112 | 0.748433017 |
| 0.921355163 | 1.030864506 | 0.302604363 | 0.74846625 |
| 0.921355163 | 1.030864506 | 0.302604363 | 0.74846625 |
| 1.172438318 | 1.030663573 | 0.302698613 | 0.748653823 |
| 0.299772546 | -1.0306163 | 0.302720789 | 0.748663129 |
| 2.568829996 | 1.030519276 | 0.302766308 | 0.74873016 |
| 1.056832252 | 1.030357418 | 0.302842255 | 0.748830944 |
| 0.350212379 | -1.030353915 | 0.302843898 | 0.748830944 |
| 0.854572026 | 1.030218371 | 0.302907508 | 0.748911927 |
| 3.254661517 | 1.030195531 | 0.302918227 | 0.748911927 |
| 2.512095857 | -1.030153551 | 0.30293793 | 0.748911927 |
| 0.167295308 | 1.030127135 | 0.302950329 | 0.748911927 |
| 0.554319935 | 1.03001312 | 0.303003847 | 0.748998687 |
| 0.145673218 | 1.029944317 | 0.303036146 | 0.749002803 |
| 0.482669176 | 1.029931088 | 0.303042356 | 0.749002803 |
| 0.439144597 | -1.029780437 | 0.303113086 | 0.74911489 |
| 2.592408618 | -1.02975601 | 0.303124555 | 0.74911489 |
| 0.625196635 | 1.029715635 | 0.303143514 | 0.749116209 |
| 0.098696448 | -1.029561291 | 0.303215994 | 0.749209691 |
| 0.372935376 | 1.0295566 | 0.303218197 | 0.749209691 |
| 1.514857602 | 1.029462033 | 0.303262612 | 0.749273899 |
| 0.19820467 | 1.029342915 | 0.303318564 | 0.749357255 |
| 0.497661207 | -1.029311734 | 0.303333211 | 0.749357255 |
| 0.419417868 | 1.029249781 | 0.303362315 | 0.74938362 |
| 1.613830539 | -1.02893832 | 0.30350866 | 0.749643137 |
| 0.523543699 | 1.028936048 | 0.303509728 | 0.749643137 |
| 0.253328511 | 1.028908476 | 0.303522685 | 0.749643137 |
| 0.29280077 | 1.028718789 | 0.303611838 | 0.749787052 |
| 0.101810563 | -1.028706027 | 0.303617837 | 0.749787052 |
| 1.085782569 | 1.028507572 | 0.303711131 | 0.749951811 |
| 0.2959926 | -1.028485634 | 0.303721445 | 0.749951811 |
| 0.602270279 | 1.028315154 | 0.303801605 | 0.750104188 |
| 0.190565528 | 1.028274323 | 0.303820806 | 0.750106043 |

| | | | |
|---|---|---|---|
| 0.407819098 | 1.028189129 | 0.303860871 | 0.750159409 |
| 0.330275192 | 1.028059847 | 0.303921677 | 0.750263967 |
| 0.3602493 | 1.027885562 | 0.304003662 | 0.750420793 |
| 0.384717271 | -1.02761443 | 0.304131234 | 0.750689079 |
| 0.774014404 | -1.027576093 | 0.304149275 | 0.750689079 |
| 0.123028038 | 1.02749118 | 0.304189237 | 0.750742138 |
| 2.578389765 | -1.027293155 | 0.304282445 | 0.750926594 |
| 2.526278256 | -1.027250984 | 0.304302296 | 0.750930005 |
| 0.261860921 | 1.027076405 | 0.304384488 | 0.751050084 |
| 2.502641514 | 1.027069156 | 0.304387901 | 0.751050084 |
| 0.089265283 | 1.026963114 | 0.304437833 | 0.751102225 |
| 0.339306338 | -1.026945813 | 0.30444598 | 0.751102225 |
| 0.510848869 | -1.026820887 | 0.304504812 | 0.751201628 |
| 1.577888828 | -1.026781795 | 0.304523224 | 0.751201628 |
| 2.585898782 | -1.026628191 | 0.304595574 | 0.751334518 |
| 0.248091498 | 1.026427913 | 0.304689926 | 0.751521659 |
| 0.106535377 | -1.026388046 | 0.304708711 | 0.751522399 |
| 0.289161732 | -1.026290043 | 0.304754889 | 0.7515907 |
| 0.561046648 | -1.026124568 | 0.304832871 | 0.751618691 |
| 0.645367394 | 1.02608006 | 0.304853848 | 0.751618691 |
| 2.066506119 | 1.026061292 | 0.304862694 | 0.751618691 |
| 2.552679155 | 1.026057012 | 0.304864711 | 0.751618691 |
| 0.27660904 | -1.026049826 | 0.304868098 | 0.751618691 |
| 1.556547915 | -1.026030607 | 0.304877157 | 0.751618691 |
| 1.221527404 | 1.025762962 | 0.305003328 | 0.751868038 |
| 0.507576344 | -1.025687992 | 0.305038676 | 0.751868038 |
| 0.534992611 | 1.025687913 | 0.305038714 | 0.751868038 |
| 0.326037166 | -1.025659164 | 0.305052269 | 0.751868038 |
| 0.553312389 | -1.025432308 | 0.30515925 | 0.752032565 |
| 0.124365917 | -1.025409244 | 0.305170128 | 0.752032565 |
| 0.407181339 | -1.025360439 | 0.305193148 | 0.752032565 |
| 2.020583141 | -1.025311208 | 0.305216369 | 0.752032565 |
| 0.232893617 | -1.025309993 | 0.305216942 | 0.752032565 |
| 0.200789267 | -1.025258468 | 0.305241247 | 0.752032565 |
| 0.124455453 | 1.02523757 | 0.305251105 | 0.752032565 |
| 0.160459911 | -1.025203888 | 0.305266994 | 0.752032565 |
| 0.157092614 | -1.024974508 | 0.305375216 | 0.752244271 |
| 1.15165993 | 1.024920646 | 0.305400632 | 0.752244271 |
| 0.458665035 | -1.024904109 | 0.305408436 | 0.752244271 |
| 0.144513201 | -1.0247545 | 0.30547904 | 0.752372597 |
| 0.166708308 | -1.02470322 | 0.305503243 | 0.75238663 |
| 0.113565577 | -1.024517892 | 0.305590724 | 0.752536636 |
| 1.038595971 | 1.024495764 | 0.305601171 | 0.752536636 |
| 0.246350621 | -1.024359874 | 0.305665327 | 0.752629854 |
| 0.285891736 | -1.024298985 | 0.305694077 | 0.752629854 |

| | | | |
|---|---|---|---|
| 1.075836541 | -1.024294365 | 0.305696259 | 0.752629854 |
| 1.080243097 | -1.024258761 | 0.305713071 | 0.752629854 |
| 0.29090237 | -1.024160513 | 0.305759466 | 0.752698497 |
| 0.250888286 | 1.02405452 | 0.305809524 | 0.752711923 |
| 0.412625601 | 1.024047547 | 0.305812818 | 0.752711923 |
| 0.269597875 | 1.024031366 | 0.30582046 | 0.752711923 |
| 0.284843102 | -1.023891097 | 0.305886716 | 0.752829424 |
| 2.547656621 | 1.02383728 | 0.305912139 | 0.752846422 |
| 2.541473881 | -1.023786035 | 0.305936348 | 0.752860431 |
| 0.425790302 | 1.023743214 | 0.305956578 | 0.752864647 |
| 1.531562575 | -1.023665614 | 0.305993242 | 0.752909298 |
| 0.37524455 | -1.023578213 | 0.30603454 | 0.752916191 |
| 0.88455537 | -1.023574104 | 0.306036482 | 0.752916191 |
| 0.404032095 | -1.023515441 | 0.306064203 | 0.752916191 |
| 0.18358972 | -1.023502927 | 0.306070117 | 0.752916191 |
| 0.40047695 | 1.023446066 | 0.306096988 | 0.752936739 |
| 2.528815677 | -1.023348706 | 0.306143003 | 0.753004368 |
| 0.236326549 | -1.023280836 | 0.306175082 | 0.753037717 |
| 0.333700859 | -1.023209661 | 0.306208726 | 0.75306168 |
| 0.632422775 | 1.023181858 | 0.306221869 | 0.75306168 |
| 0.339253536 | -1.023070918 | 0.306274316 | 0.753118355 |
| 0.153822866 | 1.023052114 | 0.306283206 | 0.753118355 |
| 0.272482484 | -1.022984172 | 0.30631533 | 0.753118355 |
| 0.125431592 | -1.022919656 | 0.306345835 | 0.753118355 |
| 0.267875562 | -1.022874375 | 0.306367247 | 0.753118355 |
| 0.171068396 | 1.022825385 | 0.306390414 | 0.753118355 |
| 2.530396264 | -1.022823189 | 0.306391452 | 0.753118355 |
| 0.296031616 | -1.022819701 | 0.306393101 | 0.753118355 |
| 0.208732574 | 1.022712354 | 0.306443868 | 0.753197606 |
| 0.220189563 | -1.02266505 | 0.306466241 | 0.753207063 |
| 1.126181245 | 1.02256402 | 0.306514029 | 0.753278976 |
| 1.188466634 | 1.022421649 | 0.306581379 | 0.753398954 |
| 3.243525059 | 1.022244653 | 0.306665122 | 0.7535592 |
| 0.158419929 | 1.022102852 | 0.306732223 | 0.753612167 |
| 2.521759806 | 1.022069033 | 0.306748228 | 0.753612167 |
| 0.498972587 | 1.022066351 | 0.306749498 | 0.753612167 |
| 0.291720197 | 1.022009183 | 0.306776554 | 0.753612167 |
| 0.209412129 | 1.021995992 | 0.306782797 | 0.753612167 |
| 0.160463561 | -1.021964106 | 0.306797889 | 0.753612167 |
| 0.16887619 | -1.021919457 | 0.306819023 | 0.753618548 |
| 0.330209667 | 1.021767019 | 0.306891183 | 0.753750254 |
| 0.580953741 | 1.021425687 | 0.3070528 | 0.753973046 |
| 0.413702032 | 1.021404377 | 0.307062892 | 0.753973046 |
| 0.111925628 | 1.021398914 | 0.30706548 | 0.753973046 |
| 0.131717434 | 1.021363548 | 0.307082229 | 0.753973046 |

| | | | |
|---|---|---|---|
| 0.547273633 | 1.021314023 | 0.307105685 | 0.753973046 |
| 1.300368107 | -1.021304184 | 0.307110345 | 0.753973046 |
| 1.577664738 | -1.021301316 | 0.307111703 | 0.753973046 |
| 0.454289643 | 1.0212217 | 0.307149413 | 0.754020097 |
| 0.353784997 | -1.020802576 | 0.307347984 | 0.754421825 |
| 1.096103987 | 1.020781755 | 0.30735785 | 0.754421825 |
| 0.458011701 | 1.020758813 | 0.307368723 | 0.754421825 |
| 0.582640161 | -1.020573503 | 0.307456548 | 0.754500364 |
| 0.141009258 | -1.020547028 | 0.307469097 | 0.754500364 |
| 0.244338455 | -1.020514756 | 0.307484395 | 0.754500364 |
| 0.544035788 | -1.020505438 | 0.307488811 | 0.754500364 |
| 0.361124226 | 1.020469955 | 0.307505631 | 0.754500364 |
| 0.345046573 | 1.020456384 | 0.307512065 | 0.754500364 |
| 1.05124803 | 1.020241951 | 0.307613726 | 0.754704253 |
| 0.635468304 | 1.020169189 | 0.307648227 | 0.754743355 |
| 1.136763846 | -1.020087607 | 0.307686914 | 0.75479272 |
| 0.235235642 | -1.019913941 | 0.307769277 | 0.754905282 |
| 1.97672603 | 1.019881929 | 0.307784461 | 0.754905282 |
| 0.406705753 | -1.01987216 | 0.307789095 | 0.754905282 |
| 0.585950062 | -1.019834269 | 0.307807068 | 0.754905282 |
| 2.518489506 | -1.019719181 | 0.307861662 | 0.754953727 |
| 0.419629437 | -1.019712431 | 0.307864865 | 0.754953727 |
| 0.162746246 | -1.019647039 | 0.307895887 | 0.754953727 |
| 0.332817909 | 1.019636064 | 0.307901095 | 0.754953727 |
| 0.280716794 | 1.019592022 | 0.30792199 | 0.754959433 |
| 0.239595787 | 1.019478919 | 0.307975656 | 0.755045479 |
| 0.13359546 | -1.019397573 | 0.308014258 | 0.755050859 |
| 1.553543385 | -1.019377958 | 0.308023566 | 0.755050859 |
| 1.968105875 | -1.019313412 | 0.308054199 | 0.755050859 |
| 2.536877621 | -1.019303366 | 0.308058967 | 0.755050859 |
| 0.176219035 | 1.019227128 | 0.30809515 | 0.755050859 |
| 3.195204599 | -1.019202041 | 0.308107058 | 0.755050859 |
| 0.532995915 | 1.019200381 | 0.308107846 | 0.755050859 |
| 0.340780562 | 1.019140165 | 0.308136428 | 0.755075392 |
| 0.125778381 | 1.019012453 | 0.308197054 | 0.755178439 |
| 1.057492765 | -1.01886762 | 0.308265818 | 0.755301411 |
| 0.639754621 | 1.018777639 | 0.308308544 | 0.755360577 |
| 1.181959612 | -1.018675307 | 0.308357139 | 0.755394017 |
| 1.024682463 | -1.01863193 | 0.30837774 | 0.755394017 |
| 0.368712099 | -1.018631528 | 0.308377931 | 0.755394017 |
| 0.702087971 | -1.018554595 | 0.308414469 | 0.755395668 |
| 2.503178001 | -1.018551872 | 0.308415763 | 0.755395668 |
| 0.403823064 | 1.018450214 | 0.308464049 | 0.755447408 |
| 0.274515119 | -1.018429163 | 0.308474049 | 0.755447408 |
| 0.385450143 | 1.018331121 | 0.308520624 | 0.755515962 |

| | | | |
| --- | --- | --- | --- |
| 0.280407608 | 1.018144791 | 0.308609152 | 0.755666405 |
| 0.208049527 | -1.018123582 | 0.30861923 | 0.755666405 |
| 2.515779317 | 1.017984152 | 0.308685488 | 0.755756591 |
| 0.457808941 | -1.017886262 | 0.308732011 | 0.755756591 |
| 3.229138845 | -1.017851236 | 0.308748659 | 0.755756591 |
| 0.50481652 | -1.017841281 | 0.308753391 | 0.755756591 |
| 0.347049972 | -1.017827048 | 0.308760156 | 0.755756591 |
| 0.283611505 | -1.017811404 | 0.308767592 | 0.755756591 |
| 0.35600919 | -1.017670388 | 0.308834624 | 0.755802397 |
| 1.118269706 | -1.017634527 | 0.308851672 | 0.755802397 |
| 0.516709659 | 1.017630886 | 0.308853403 | 0.755802397 |
| 0.185665041 | -1.017615617 | 0.308860663 | 0.755802397 |
| 0.591142682 | 1.017544083 | 0.308894672 | 0.755840129 |
| 0.102736657 | -1.017486864 | 0.308921878 | 0.75586121 |
| 0.303799789 | -1.017290353 | 0.309015324 | 0.75603767 |
| 1.088978972 | 1.017256997 | 0.309031188 | 0.75603767 |
| 1.702315699 | -1.017158997 | 0.309077798 | 0.756106204 |
| 0.139929894 | -1.01697718 | 0.309164286 | 0.756251266 |
| 0.22251562 | -1.0169551 | 0.30917479 | 0.756251266 |
| 0.168650551 | 1.016897706 | 0.309202095 | 0.756251266 |
| 0.073883633 | 1.016877944 | 0.309211497 | 0.756251266 |
| 0.172384926 | -1.016780647 | 0.309257791 | 0.756318992 |
| 0.363860367 | -1.016728124 | 0.309282783 | 0.75633462 |
| 1.063055688 | 1.016679283 | 0.309306024 | 0.756345964 |
| 0.545650156 | 1.016398446 | 0.309439685 | 0.756597424 |
| 0.407695912 | -1.01638502 | 0.309446076 | 0.756597424 |
| 0.464706484 | -1.016326042 | 0.309474151 | 0.756620568 |
| 1.559834323 | -1.016172523 | 0.309547238 | 0.75675375 |
| 1.019560734 | 1.016118791 | 0.309572822 | 0.756770791 |
| 2.501351099 | 1.015919933 | 0.309667516 | 0.756890724 |
| 0.865004904 | 1.015902892 | 0.309675631 | 0.756890724 |
| 0.226712874 | 1.015898483 | 0.309677731 | 0.756890724 |
| 0.635930766 | 1.015799886 | 0.30972469 | 0.756959994 |
| 0.573406015 | -1.015419752 | 0.309905781 | 0.757357051 |
| 0.120230791 | -1.015247512 | 0.309987858 | 0.757468211 |
| 0.175654705 | -1.015246106 | 0.309988528 | 0.757468211 |
| 0.113542811 | -1.015075977 | 0.310069612 | 0.75762081 |
| 0.161050854 | 1.014917679 | 0.31014507 | 0.757733091 |
| 0.519264459 | 1.014850266 | 0.310177208 | 0.757733091 |
| 0.260558741 | 1.014785388 | 0.31020814 | 0.757733091 |
| 1.559602894 | 1.014785244 | 0.310208209 | 0.757733091 |
| 0.268550243 | 1.014748819 | 0.310225576 | 0.757733091 |
| 0.439014875 | 1.014729886 | 0.310234604 | 0.757733091 |
| 0.165666403 | 1.014705939 | 0.310246022 | 0.757733091 |
| 1.67258775 | 1.014622065 | 0.310286017 | 0.757744488 |

| | | | |
|---|---|---|---|
| 0.210741182 | -1.014591449 | 0.310300617 | 0.757744488 |
| 1.030130494 | -1.014578904 | 0.3103066 | 0.757744488 |
| 0.111610666 | 1.014507713 | 0.310340551 | 0.757781882 |
| 0.781416364 | 1.014419226 | 0.310382754 | 0.757790838 |
| 0.464088439 | -1.014416251 | 0.310384173 | 0.757790838 |
| 0.133759251 | -1.014362232 | 0.310409939 | 0.757790838 |
| 0.34872043 | 1.014315274 | 0.310432338 | 0.757790838 |
| 0.309927504 | -1.014277796 | 0.310450216 | 0.757790838 |
| 1.048493644 | 1.014265571 | 0.310456048 | 0.757790838 |
| 0.235692644 | 1.014183362 | 0.310495266 | 0.757825555 |
| 0.118156044 | -1.014157617 | 0.310507549 | 0.757825555 |
| 0.446167952 | -1.013893445 | 0.310633599 | 0.758077386 |
| 0.341460417 | -1.013840001 | 0.310659104 | 0.758077386 |
| 0.445832235 | 1.013797938 | 0.310679179 | 0.758077386 |
| 0.38472906 | 1.013756226 | 0.310699087 | 0.758077386 |
| 1.976484983 | 1.01374602 | 0.310703959 | 0.758077386 |
| 0.12171451 | -1.013686563 | 0.310732338 | 0.758101133 |
| 0.350435652 | -1.013643262 | 0.310753007 | 0.758106069 |
| 3.256945311 | 1.013514363 | 0.310814539 | 0.758210688 |
| 1.520267498 | -1.013395037 | 0.310871509 | 0.758236751 |
| 2.505059669 | 1.013336367 | 0.310899522 | 0.758236751 |
| 0.670459217 | 1.01332637 | 0.310904296 | 0.758236751 |
| 0.482947021 | -1.013297978 | 0.310917853 | 0.758236751 |
| 1.522006397 | 1.013296688 | 0.310918469 | 0.758236751 |
| 0.26509008 | -1.013143143 | 0.310991794 | 0.758362675 |
| 1.1594399 | -1.013075431 | 0.311024133 | 0.758362675 |
| 0.220278373 | 1.013071393 | 0.311026061 | 0.758362675 |
| 0.29086612 | -1.012981211 | 0.311069135 | 0.758422218 |
| 0.225081616 | -1.012821318 | 0.311145516 | 0.758544865 |
| 0.19668469 | -1.012797798 | 0.311156753 | 0.758544865 |
| 0.447196403 | -1.012605655 | 0.311248557 | 0.75869944 |
| 0.440904115 | -1.012586981 | 0.311257481 | 0.75869944 |
| 0.142685312 | 1.012542381 | 0.311278794 | 0.758705905 |
| 2.039636099 | 1.012496701 | 0.311300623 | 0.758713628 |
| 0.562560919 | -1.0123654 | 0.311363375 | 0.758821082 |
| 0.298830461 | 1.012265634 | 0.311411062 | 0.75889181 |
| 0.459000198 | 1.012039876 | 0.311518988 | 0.759057456 |
| 0.309131834 | 1.012034592 | 0.311521514 | 0.759057456 |
| 0.283405849 | 1.011991142 | 0.311542289 | 0.759057456 |
| 0.069706079 | 1.011967251 | 0.311553712 | 0.759057456 |
| 0.134418541 | 1.011751009 | 0.311657119 | 0.759209689 |
| 0.480876522 | -1.011728112 | 0.311668071 | 0.759209689 |
| 0.114466252 | -1.011719446 | 0.311672215 | 0.759209689 |
| 0.305963879 | -1.011566902 | 0.311745178 | 0.759261478 |
| 2.502552754 | 1.011560378 | 0.311748299 | 0.759261478 |

| | | | |
|---|---|---|---|
| 0.207655645 | -1.011557869 | 0.311749499 | 0.759261478 |
| 0.171851517 | 1.01128352 | 0.311880752 | 0.759535645 |
| 0.548850192 | -1.011126577 | 0.311955852 | 0.759673036 |
| 0.313556988 | 1.011054692 | 0.311990254 | 0.759693881 |
| 0.142566301 | 1.011030606 | 0.312001781 | 0.759693881 |
| 0.342445638 | -1.010883305 | 0.312072285 | 0.759820048 |
| 0.374696875 | 1.010733297 | 0.312144096 | 0.75988599 |
| 0.067193665 | 1.010684923 | 0.312167256 | 0.75988599 |
| 0.152825231 | 1.01067843 | 0.312170364 | 0.75988599 |
| 0.289364661 | -1.010659119 | 0.31217961 | 0.75988599 |
| 0.691640716 | 1.010615886 | 0.312200309 | 0.75988599 |
| 0.712777151 | -1.010450175 | 0.312279659 | 0.75988599 |
| 1.969549693 | -1.010449569 | 0.31227995 | 0.75988599 |
| 0.196332788 | 1.010344222 | 0.312330401 | 0.75988599 |
| 0.117728635 | -1.010326259 | 0.312339005 | 0.75988599 |
| 0.256525146 | -1.010313962 | 0.312344894 | 0.75988599 |
| 0.193501321 | -1.010267692 | 0.312367055 | 0.75988599 |
| 1.243210701 | 1.010266808 | 0.312367479 | 0.75988599 |
| 1.243210701 | 1.010266808 | 0.312367479 | 0.75988599 |
| 1.243210701 | 1.010266808 | 0.312367479 | 0.75988599 |
| 0.598197023 | 1.010241263 | 0.312379714 | 0.75988599 |
| 0.24815761 | -1.010000193 | 0.312495197 | 0.760121432 |
| 0.276752256 | -1.009910094 | 0.312538366 | 0.760128538 |
| 2.520624528 | 1.009894198 | 0.312545983 | 0.760128538 |
| 0.233532794 | 1.009877037 | 0.312554206 | 0.760128538 |
| 0.720775713 | -1.009796743 | 0.312592681 | 0.760165547 |
| 0.966741133 | -1.009767245 | 0.312606817 | 0.760165547 |
| 0.275824882 | -1.009647194 | 0.31266435 | 0.760259982 |
| 2.543929149 | 1.009566891 | 0.312702839 | 0.760308099 |
| 0.388296768 | 1.009464712 | 0.312751817 | 0.760375202 |
| 1.226163667 | 1.009381534 | 0.312791691 | 0.760375202 |
| 0.360108053 | 1.009375281 | 0.312794689 | 0.760375202 |
| 0.459089295 | -1.00929641 | 0.312832501 | 0.760375202 |
| 0.15143133 | -1.009247744 | 0.312855835 | 0.760375202 |
| 0.166081313 | 1.00923337 | 0.312862726 | 0.760375202 |
| 2.517570004 | -1.009206829 | 0.312875452 | 0.760375202 |
| 0.113347306 | 1.009197237 | 0.312880051 | 0.760375202 |
| 0.26078892 | -1.009131061 | 0.312911783 | 0.760377762 |
| 0.586327745 | 1.009045952 | 0.312952597 | 0.760377762 |
| 0.10844807 | -1.009006717 | 0.312971413 | 0.760377762 |
| 0.456994321 | -1.008990669 | 0.312979109 | 0.760377762 |
| 0.391165476 | -1.008960025 | 0.312993806 | 0.760377762 |
| 0.451768498 | 1.008937689 | 0.313004519 | 0.760377762 |
| 0.1732752 | -1.008895918 | 0.313024553 | 0.760377762 |
| 0.315787766 | 1.008883063 | 0.313030719 | 0.760377762 |

| | | | |
|---|---|---|---|
| 1.637033522 | 1.008789665 | 0.313075519 | 0.760441152 |
| 0.341358088 | -1.008735595 | 0.313101456 | 0.760458721 |
| 0.424359956 | -1.008663844 | 0.313135877 | 0.760496894 |
| 0.645071549 | -1.008617159 | 0.313158275 | 0.760505862 |
| 1.121735496 | -1.008511234 | 0.313209097 | 0.760583855 |
| 0.326656944 | 1.008471472 | 0.313228176 | 0.760584759 |
| 0.609444664 | -1.00829559 | 0.313312579 | 0.760704076 |
| 0.131541912 | -1.008291101 | 0.313314734 | 0.760704076 |
| 2.520175835 | -1.008189753 | 0.313363376 | 0.760743469 |
| 1.666264692 | 1.008121925 | 0.313395933 | 0.760743469 |
| 0.216323384 | -1.008121109 | 0.313396325 | 0.760743469 |
| 0.227107721 | -1.008101366 | 0.313405802 | 0.760743469 |
| 0.468595957 | 1.008052844 | 0.313429094 | 0.760754588 |
| 0.559115282 | 1.007885607 | 0.313509382 | 0.760858489 |
| 0.138608465 | -1.007823505 | 0.3135392 | 0.760858489 |
| 1.091484032 | 1.007816972 | 0.313542336 | 0.760858489 |
| 0.296038494 | 1.007807769 | 0.313546755 | 0.760858489 |
| 1.257679243 | -1.007739706 | 0.313579438 | 0.760892384 |
| 0.484915751 | -1.007688415 | 0.313604068 | 0.760906738 |
| 0.569816705 | -1.007541596 | 0.313674579 | 0.760970035 |
| 1.105686494 | -1.00752435 | 0.313682862 | 0.760970035 |
| 0.409774535 | 1.007505308 | 0.313692008 | 0.760970035 |
| 0.365396218 | 1.007478215 | 0.313705021 | 0.760970035 |
| 1.497229795 | 1.007022053 | 0.313924177 | 0.761456221 |
| 1.548688746 | -1.006899419 | 0.313983111 | 0.761553739 |
| 0.130529948 | 1.006761627 | 0.314049339 | 0.761668935 |
| 0.380471376 | 1.006692076 | 0.314082771 | 0.761704581 |
| 0.41103119 | -1.006547084 | 0.314152474 | 0.761828182 |
| 0.393477735 | 1.00638358 | 0.314231089 | 0.761962948 |
| 0.331848396 | -1.006323849 | 0.314259812 | 0.761962948 |
| 0.369116042 | 1.006250755 | 0.314294962 | 0.761962948 |
| 0.529702552 | 1.006247939 | 0.314296317 | 0.761962948 |
| 0.148208814 | -1.006236639 | 0.314301751 | 0.761962948 |
| 0.119130018 | -1.00603486 | 0.314398802 | 0.762027626 |
| 0.738254174 | -1.006026641 | 0.314402755 | 0.762027626 |
| 0.191771805 | 1.006026203 | 0.314402966 | 0.762027626 |
| 0.189676725 | 1.006025301 | 0.3144034 | 0.762027626 |
| 0.197609699 | 1.005982759 | 0.314423864 | 0.762031799 |
| 0.205831035 | 1.005873519 | 0.314476416 | 0.762098598 |
| 2.575133976 | -1.005810441 | 0.314506764 | 0.762098598 |
| 0.14073341 | 1.005751117 | 0.314535307 | 0.762098598 |
| 0.371040648 | 1.005742066 | 0.314539662 | 0.762098598 |
| 0.132644971 | 1.005730668 | 0.314545147 | 0.762098598 |
| 0.171552774 | 1.005452225 | 0.314679143 | 0.76234285 |
| 0.522442462 | -1.005413452 | 0.314697805 | 0.76234285 |

| | | | |
|---|---|---|---|
| 0.121657313 | 1.005339868 | 0.314733224 | 0.76234285 |
| 1.613874895 | 1.00533271 | 0.31473667 | 0.76234285 |
| 0.48147984 | 1.005326396 | 0.314739709 | 0.76234285 |
| 0.598913366 | -1.005166804 | 0.314816537 | 0.762483515 |
| 0.110217667 | 1.00504492 | 0.31487522 | 0.762511018 |
| 0.121235971 | -1.005030389 | 0.314882217 | 0.762511018 |
| 0.145083411 | -1.005021371 | 0.314886559 | 0.762511018 |
| 0.526221875 | -1.004981148 | 0.314905928 | 0.762511018 |
| 1.563801293 | -1.004948469 | 0.314921664 | 0.762511018 |
| 1.615609579 | -1.004842279 | 0.314972802 | 0.762544015 |
| 1.615609579 | -1.004842279 | 0.314972802 | 0.762544015 |
| 0.268553927 | 1.004732991 | 0.315025438 | 0.762604609 |
| 0.215731397 | -1.004712424 | 0.315035344 | 0.762604609 |
| 0.193268605 | 1.00465145 | 0.315064714 | 0.762630299 |
| 3.203931333 | -1.00453868 | 0.315119037 | 0.762643138 |
| 0.090541702 | 1.004526234 | 0.315125033 | 0.762643138 |
| 0.091673108 | -1.004499308 | 0.315138005 | 0.762643138 |
| 0.762647365 | -1.004484688 | 0.315145048 | 0.762643138 |
| 0.502901211 | -1.004390894 | 0.315190237 | 0.76267024 |
| 0.846225794 | -1.004363823 | 0.315203281 | 0.76267024 |
| 0.273903377 | 1.004344644 | 0.315212522 | 0.76267024 |
| 0.209635841 | -1.004206772 | 0.315278958 | 0.762785593 |
| 0.271170801 | 1.00402524 | 0.315366448 | 0.76292139 |
| 0.51392807 | 1.004012444 | 0.315372616 | 0.76292139 |
| 3.223216728 | 1.003901342 | 0.31542617 | 0.76300279 |
| 0.071457656 | 1.003863555 | 0.315444385 | 0.76300279 |
| 0.31481412 | -1.003825848 | 0.315462563 | 0.76300279 |
| 0.455694888 | 1.003773967 | 0.315487575 | 0.763017895 |
| 1.999553338 | 1.003715154 | 0.315515931 | 0.763041084 |
| 0.239099205 | 1.003587924 | 0.315577278 | 0.763056846 |
| 0.100601741 | -1.003586239 | 0.31557809 | 0.763056846 |
| 3.250242363 | -1.003584868 | 0.315578751 | 0.763056846 |
| 1.567848827 | -1.003366229 | 0.315684192 | 0.763266406 |
| 0.510396633 | -1.003230378 | 0.315749719 | 0.763379442 |
| 0.920259333 | -1.003134093 | 0.315796167 | 0.76342178 |
| 1.973694184 | 1.003108201 | 0.315808658 | 0.76342178 |
| 1.105010399 | -1.003057041 | 0.31583334 | 0.76342178 |
| 0.319601595 | 1.003038392 | 0.315842338 | 0.76342178 |
| 0.122296395 | -1.002981943 | 0.315869574 | 0.763442226 |
| 0.218038612 | 1.002872015 | 0.315922617 | 0.763524905 |
| 2.5187755 | 1.002833215 | 0.31594134 | 0.763524905 |
| 1.12105434 | -1.002789596 | 0.31596239 | 0.763530392 |
| 0.193508376 | -1.002700246 | 0.316005511 | 0.7635663 |
| 2.549810115 | 1.002652713 | 0.316028453 | 0.7635663 |
| 3.251445799 | -1.0026256 | 0.316041539 | 0.7635663 |

| | | | |
|---|---|---|---|
| 0.375210342 | -1.002603161 | 0.31605237 | 0.7635663 |
| 0.127442495 | -1.002464734 | 0.316119191 | 0.763682357 |
| 0.111153287 | 1.002387877 | 0.316156295 | 0.763726614 |
| 0.62919832 | -1.002336519 | 0.31618109 | 0.763741134 |
| 0.140439737 | -1.002293837 | 0.316201698 | 0.763745539 |
| 0.174726102 | -1.002154647 | 0.316268908 | 0.763862496 |
| 0.138572023 | -1.001950118 | 0.316367685 | 0.764032131 |
| 1.525684638 | -1.001931398 | 0.316376727 | 0.764032131 |
| 0.929437812 | -1.001880855 | 0.31640114 | 0.764036133 |
| 0.713871429 | -1.001817358 | 0.316431812 | 0.764036133 |
| 0.280799622 | 1.001811257 | 0.316434759 | 0.764036133 |
| 0.116143484 | 1.001529851 | 0.316570716 | 0.764280204 |
| 0.083214601 | 1.001524214 | 0.31657344 | 0.764280204 |
| 0.293524228 | 1.001363512 | 0.316651098 | 0.764389766 |
| 0.584136929 | -1.001352494 | 0.316656423 | 0.764389766 |
| 0.1481138 | -1.001178961 | 0.316740296 | 0.764489671 |
| 2.017115208 | 1.00117382 | 0.316742781 | 0.764489671 |
| 0.422377448 | 1.00115016 | 0.316754218 | 0.764489671 |
| 1.029080288 | 1.001075934 | 0.316790099 | 0.764496238 |
| 0.88128323 | 1.001066736 | 0.316794545 | 0.764496238 |
| 0.245790096 | -1.000928417 | 0.316861417 | 0.764595064 |
| 0.220773551 | -1.000904237 | 0.316873108 | 0.764595064 |
| 0.311246051 | -1.000808074 | 0.316919605 | 0.764661879 |
| 1.177612584 | 1.000513023 | 0.317062299 | 0.764960772 |
| 0.532154955 | -1.000420716 | 0.317106949 | 0.765004474 |
| 0.157571952 | 1.000397782 | 0.317118043 | 0.765004474 |
| 0.655808157 | 1.000309704 | 0.317160653 | 0.765006477 |
| 0.185172314 | -1.000243031 | 0.31719291 | 0.765006477 |
| 0.157565305 | -1.000240562 | 0.317194104 | 0.765006477 |
| 0.366681758 | -1.00017002 | 0.317228235 | 0.765006477 |
| 1.991835565 | 1.000112567 | 0.317256035 | 0.765006477 |
| 0.348003438 | -1.000102263 | 0.317261021 | 0.765006477 |
| 1.977418684 | -1.000080394 | 0.317271603 | 0.765006477 |
| 2.031072642 | 1.000068586 | 0.317277317 | 0.765006477 |
| 0.682353188 | -1.000046067 | 0.317288215 | 0.765006477 |
| 0.06411933 | 0.999963227 | 0.317328304 | 0.765021185 |
| 0.458434475 | -0.999955701 | 0.317331947 | 0.765021185 |
| 0.391840122 | -0.999770149 | 0.317421755 | 0.765170555 |
| 0.510525844 | -0.999749925 | 0.317431545 | 0.765170555 |
| 2.540197599 | -0.999668071 | 0.317471169 | 0.7652207 |
| 1.967441979 | -0.999552267 | 0.317527233 | 0.765310465 |
| 0.476648375 | 0.999382469 | 0.317609449 | 0.765435941 |
| 0.748581449 | -0.999350154 | 0.317625097 | 0.765435941 |
| 0.389579251 | 0.999328112 | 0.317635772 | 0.765435941 |
| 0.657122631 | 0.999174329 | 0.317710249 | 0.765570041 |

| | | | |
|---|---|---|---|
| 2.502754712 | -0.998988297 | 0.317800361 | 0.765741796 |
| 0.061420949 | 0.998932721 | 0.317827284 | 0.765747764 |
| 0.125782731 | 0.998905431 | 0.317840505 | 0.765747764 |
| 2.520824121 | -0.998815736 | 0.317883962 | 0.765807081 |
| 0.070727332 | -0.998563672 | 0.318006106 | 0.766055945 |
| 1.02061254 | -0.998460409 | 0.318056153 | 0.766131114 |
| 2.531123487 | -0.998421471 | 0.318075026 | 0.766131186 |
| 0.68989352 | 0.99837448 | 0.318097804 | 0.766140662 |
| 0.497968251 | -0.998211887 | 0.318176624 | 0.766282874 |
| 0.340116653 | -0.998140597 | 0.318211187 | 0.766282874 |
| 0.265409001 | -0.998120547 | 0.318220908 | 0.766282874 |
| 1.575641745 | 0.998072976 | 0.318243973 | 0.766282874 |
| 3.245565001 | 0.998014335 | 0.318272407 | 0.766282874 |
| 0.141082874 | -0.998010802 | 0.318274121 | 0.766282874 |
| 0.825743111 | -0.997924629 | 0.318315908 | 0.766282874 |
| 0.455642904 | -0.997879829 | 0.318337634 | 0.766282874 |
| 0.287044731 | -0.997838024 | 0.318357909 | 0.766282874 |
| 1.117628958 | 0.997824931 | 0.318364258 | 0.766282874 |
| 0.67379029 | 0.997797957 | 0.318377341 | 0.766282874 |
| 0.224552821 | -0.997783308 | 0.318384446 | 0.766282874 |
| 0.143273445 | 0.997747402 | 0.318401861 | 0.766282874 |
| 0.299680226 | -0.997656269 | 0.318446066 | 0.766318223 |
| 0.305844349 | -0.997639407 | 0.318454245 | 0.766318223 |
| 1.173315109 | -0.997560334 | 0.318492604 | 0.76636517 |
| 1.059361213 | 0.997372426 | 0.318583771 | 0.766539173 |
| 0.153572393 | -0.99721507 | 0.318660128 | 0.766666256 |
| 0.167871867 | 0.997152202 | 0.318690638 | 0.766666256 |
| 1.554512272 | -0.99714701 | 0.318693157 | 0.766666256 |
| 0.347921411 | 0.996983973 | 0.318772289 | 0.766708181 |
| 0.452800168 | -0.996980415 | 0.318774016 | 0.766708181 |
| 0.105812828 | 0.996964984 | 0.318781507 | 0.766708181 |
| 0.922994247 | -0.996955697 | 0.318786015 | 0.766708181 |
| 0.586937031 | -0.996758184 | 0.3188819 | 0.766872915 |
| 2.520415911 | 0.996736875 | 0.318892246 | 0.766872915 |
| 1.602325649 | -0.996676255 | 0.318921679 | 0.766872915 |
| 0.079475805 | -0.99665921 | 0.318929955 | 0.766872915 |
| 0.213802872 | -0.99650392 | 0.319005363 | 0.766999315 |
| 0.322799235 | 0.996473261 | 0.319020252 | 0.766999315 |
| 0.124479651 | -0.996353131 | 0.319078597 | 0.767094229 |
| 0.529556558 | 0.996259908 | 0.319123878 | 0.767157727 |
| 3.226973715 | -0.996190496 | 0.319157596 | 0.767179604 |
| 0.129602204 | 0.996163488 | 0.319170717 | 0.767179604 |
| 0.17015445 | -0.996073785 | 0.319214296 | 0.767238995 |
| 0.719437074 | -0.996019287 | 0.319240774 | 0.76725728 |
| 0.273508049 | -0.995680429 | 0.319405442 | 0.767526839 |

| | | | |
| --- | --- | --- | --- |
| 0.602851366 | -0.995643376 | 0.319423452 | 0.767526839 |
| 0.399587078 | -0.995625418 | 0.31943218 | 0.767526839 |
| 0.624533693 | -0.995580173 | 0.319454172 | 0.767526839 |
| 1.97695138 | -0.99555625 | 0.319465801 | 0.767526839 |
| 0.420076303 | 0.995555432 | 0.319466199 | 0.767526839 |
| 0.26204556 | 0.995437074 | 0.319523735 | 0.767601926 |
| 0.323491252 | -0.995413469 | 0.319535211 | 0.767601926 |
| 0.198385674 | -0.995368213 | 0.319557213 | 0.767609426 |
| 0.328178474 | -0.995249981 | 0.319614699 | 0.767684199 |
| 2.48243685 | 0.995189398 | 0.319644157 | 0.767684199 |
| 0.97395396 | -0.995176926 | 0.319650222 | 0.767684199 |
| 0.590186049 | 0.995130481 | 0.319672808 | 0.767684199 |
| 2.532260885 | -0.995062098 | 0.319706063 | 0.767684199 |
| 0.352366927 | 0.995056538 | 0.319708767 | 0.767684199 |
| 0.17016959 | -0.99503239 | 0.319720511 | 0.767684199 |
| 1.951311198 | -0.994928097 | 0.319771236 | 0.767760655 |
| 0.945269285 | 0.994877752 | 0.319795725 | 0.767774111 |
| 0.400000047 | 0.994753024 | 0.319856399 | 0.767874436 |
| 0.12525211 | 0.994678771 | 0.319892523 | 0.767882024 |
| 0.977484229 | 0.994661427 | 0.319900961 | 0.767882024 |
| 1.498980924 | 0.994619196 | 0.319921508 | 0.767882024 |
| 0.67259273 | 0.994521537 | 0.319969026 | 0.767882024 |
| 0.405100581 | -0.994519364 | 0.319970083 | 0.767882024 |
| 0.171318065 | 0.994513621 | 0.319972878 | 0.767882024 |
| 0.262253035 | -0.994394644 | 0.320030775 | 0.767961422 |
| 0.576049498 | 0.994364583 | 0.320045404 | 0.767961422 |
| 1.101733394 | 0.994312829 | 0.320070592 | 0.767961422 |
| 0.286319923 | -0.994284283 | 0.320084485 | 0.767961422 |
| 0.59663254 | 0.994251577 | 0.320100404 | 0.767961422 |
| 0.25625457 | -0.994166804 | 0.320141667 | 0.768015098 |
| 0.761948534 | 0.994031925 | 0.320207325 | 0.768071415 |
| 0.156867237 | 0.99402211 | 0.320212103 | 0.768071415 |
| 0.721173195 | -0.993993117 | 0.320226219 | 0.768071415 |
| 0.453956636 | 0.993963359 | 0.320240706 | 0.768071415 |
| 2.011312597 | -0.993710481 | 0.320363839 | 0.768259188 |
| 0.136639321 | 0.993703773 | 0.320367105 | 0.768259188 |
| 0.084605093 | 0.993686159 | 0.320375683 | 0.768259188 |
| 0.320573985 | -0.993397808 | 0.320516129 | 0.768550648 |
| 0.254670473 | -0.993354772 | 0.320537094 | 0.768555592 |
| 0.563385983 | -0.99321689 | 0.320604269 | 0.768671327 |
| 0.620939163 | -0.993163983 | 0.320630047 | 0.768687804 |
| 0.57656784 | -0.993059887 | 0.320680771 | 0.768764079 |
| 0.134608002 | -0.993020364 | 0.320700031 | 0.768764923 |
| 1.588846087 | -0.992923702 | 0.320747138 | 0.768799406 |
| 0.110471709 | 0.992888852 | 0.320764123 | 0.768799406 |

| | | | |
|---|---|---|---|
| 0.154251352 | -0.992803335 | 0.320805804 | 0.768799406 |
| 0.12778239 | 0.992802552 | 0.320806186 | 0.768799406 |
| 0.637211829 | -0.992751017 | 0.320831306 | 0.768799406 |
| 0.682275947 | 0.992689085 | 0.320861496 | 0.768799406 |
| 0.373509071 | -0.992663757 | 0.320873843 | 0.768799406 |
| 1.956273901 | -0.992652968 | 0.320879102 | 0.768799406 |
| 1.060266993 | -0.992624624 | 0.32089292 | 0.768799406 |
| 1.166029406 | -0.992602912 | 0.320903505 | 0.768799406 |
| 1.090651794 | -0.992536134 | 0.320936062 | 0.768832101 |
| 0.142611896 | 0.992455931 | 0.320975167 | 0.768849624 |
| 0.219761988 | 0.992435946 | 0.320984911 | 0.768849624 |
| 0.732042597 | 0.992351446 | 0.321026116 | 0.768849624 |
| 0.103986467 | -0.992325919 | 0.321038564 | 0.768849624 |
| 0.358291151 | 0.992302828 | 0.321049824 | 0.768849624 |
| 2.547769842 | -0.992269761 | 0.32106595 | 0.768849624 |
| 2.558849666 | -0.992231868 | 0.32108443 | 0.768849624 |
| 0.305985083 | -0.99208533 | 0.321155902 | 0.768849624 |
| 0.326085362 | -0.992070603 | 0.321163086 | 0.768849624 |
| 1.596337271 | -0.992051057 | 0.32117262 | 0.768849624 |
| 0.233470669 | 0.992021625 | 0.321186977 | 0.768849624 |
| 0.290205956 | -0.991988006 | 0.321203376 | 0.768849624 |
| 0.232258193 | -0.991967157 | 0.321213547 | 0.768849624 |
| 0.469678409 | -0.991954135 | 0.321219899 | 0.768849624 |
| 2.51186359 | 0.991924052 | 0.321234575 | 0.768849624 |
| 0.568140556 | -0.991900757 | 0.32124594 | 0.768849624 |
| 1.18257951 | 0.991741676 | 0.321323556 | 0.768990118 |
| 0.699342998 | -0.991539732 | 0.321422101 | 0.769180682 |
| 0.220645521 | 0.991318546 | 0.32153006 | 0.769361606 |
| 0.14932165 | -0.991307298 | 0.321535551 | 0.769361606 |
| 0.370017587 | 0.991170511 | 0.321602327 | 0.769369586 |
| 1.10432491 | 0.991137549 | 0.32161842 | 0.769369586 |
| 0.29045626 | -0.991096719 | 0.321638355 | 0.769369586 |
| 0.262809007 | -0.991059077 | 0.321656734 | 0.769369586 |
| 0.197353478 | -0.991036662 | 0.321667679 | 0.769369586 |
| 0.106926624 | -0.990989739 | 0.321690591 | 0.769369586 |
| 0.621768788 | -0.990965783 | 0.321702289 | 0.769369586 |
| 1.971262666 | 0.990964514 | 0.321702908 | 0.769369586 |
| 0.304934257 | -0.990951646 | 0.321709192 | 0.769369586 |
| 1.552821082 | -0.99088653 | 0.32174099 | 0.769400376 |
| 0.200119546 | -0.990766231 | 0.321799742 | 0.769434761 |
| 0.154545803 | 0.990756154 | 0.321804664 | 0.769434761 |
| 0.168943495 | 0.990708489 | 0.321827945 | 0.769434761 |
| 0.224823089 | -0.990651191 | 0.321855932 | 0.769434761 |
| 0.224853571 | -0.990633564 | 0.321864542 | 0.769434761 |
| 2.516488438 | -0.990624608 | 0.321868917 | 0.769434761 |

| | | | |
|---|---|---|---|
| 0.206371078 | -0.990530267 | 0.321915003 | 0.769499688 |
| 3.233394294 | -0.990408046 | 0.321974714 | 0.769597174 |
| 0.272722678 | -0.990337829 | 0.322009022 | 0.769598302 |
| 0.137461836 | 0.990323192 | 0.322016174 | 0.769598302 |
| 0.140310158 | -0.990290862 | 0.322031972 | 0.769598302 |
| 3.244284684 | -0.990149175 | 0.322101211 | 0.769718527 |
| 0.803897365 | 0.990072055 | 0.322138901 | 0.769763352 |
| 0.312059338 | 0.989999111 | 0.322174554 | 0.769802363 |
| 1.083895498 | -0.989912458 | 0.32221691 | 0.769802363 |
| 0.618145899 | -0.98986 | 0.322242553 | 0.769802363 |
| 0.51621634 | -0.989723059 | 0.322309501 | 0.769802363 |
| 0.273274942 | 0.989673018 | 0.322333968 | 0.769802363 |
| 1.084830459 | -0.989669347 | 0.322335763 | 0.769802363 |
| 0.221021169 | 0.989664032 | 0.322338361 | 0.769802363 |
| 0.965634191 | -0.989656694 | 0.322341949 | 0.769802363 |
| 0.208318384 | 0.989621059 | 0.322359373 | 0.769802363 |
| 0.346836735 | 0.989613441 | 0.322363098 | 0.769802363 |
| 1.167641212 | 0.989562354 | 0.322388078 | 0.769802363 |
| 2.562356294 | -0.989541257 | 0.322398395 | 0.769802363 |
| 1.569476327 | -0.989452444 | 0.322441826 | 0.769802363 |
| 0.312155841 | -0.989439223 | 0.322448292 | 0.769802363 |
| 0.353493686 | 0.989437169 | 0.322449296 | 0.769802363 |
| 2.542233749 | -0.989417375 | 0.322458977 | 0.769802363 |
| 3.200626269 | 0.989334565 | 0.322499478 | 0.769802363 |
| 0.729042953 | 0.989255215 | 0.32253829 | 0.769802363 |
| 0.81390611 | -0.989218465 | 0.322556266 | 0.769802363 |
| 0.533245906 | 0.989206483 | 0.322562127 | 0.769802363 |
| 0.191414941 | -0.989191844 | 0.322569288 | 0.769802363 |
| 0.64714249 | 0.989186779 | 0.322571766 | 0.769802363 |
| 0.460131103 | -0.989134603 | 0.322597289 | 0.769818089 |
| 0.602761316 | -0.989041302 | 0.322642935 | 0.769881826 |
| 2.503256029 | 0.988954814 | 0.32268525 | 0.769903015 |
| 0.192140697 | -0.988945747 | 0.322689686 | 0.769903015 |
| 0.645369891 | -0.988905476 | 0.322709391 | 0.769904848 |
| 0.664721617 | 0.988638526 | 0.32284003 | 0.770171327 |
| 0.653422049 | 0.988565338 | 0.322875852 | 0.770178939 |
| 0.169688822 | -0.988554604 | 0.322881106 | 0.770178939 |
| 0.442267675 | 0.988502497 | 0.322906612 | 0.770194593 |
| 0.619572675 | -0.988295582 | 0.323007909 | 0.77039101 |
| 0.583228878 | -0.98811704 | 0.323095331 | 0.770540212 |
| 0.596003447 | -0.988090416 | 0.323108369 | 0.770540212 |
| 0.245635114 | 0.987995061 | 0.323155067 | 0.770586481 |
| 0.258342111 | 0.987947069 | 0.323178572 | 0.770586481 |
| 2.510230758 | 0.987897808 | 0.323202699 | 0.770586481 |
| 0.146201546 | 0.987896005 | 0.323203582 | 0.770586481 |

| | | | |
|---|---|---|---|
| 0.433072607 | -0.98783402 | 0.323233943 | 0.770613679 |
| 1.540222132 | 0.98775145 | 0.32327439 | 0.770664917 |
| 0.236361438 | -0.987709014 | 0.323295179 | 0.770669288 |
| 0.118137612 | -0.987551515 | 0.323372342 | 0.770793421 |
| 2.055342166 | 0.987525337 | 0.323385168 | 0.770793421 |
| 0.104972716 | -0.987484235 | 0.323405307 | 0.770796236 |
| 0.218820946 | -0.987301183 | 0.323495011 | 0.770964839 |
| 3.234059099 | -0.987262128 | 0.323514151 | 0.770965264 |
| 0.423972788 | 0.987219119 | 0.323535231 | 0.770970309 |
| 0.387218316 | 0.98691184 | 0.323685859 | 0.771161793 |
| 0.173153368 | -0.986882463 | 0.323700262 | 0.771161793 |
| 0.128072514 | 0.986872309 | 0.323705241 | 0.771161793 |
| 0.337465975 | -0.986815498 | 0.323733095 | 0.771161793 |
| 0.337465975 | -0.986815498 | 0.323733095 | 0.771161793 |
| 0.337465975 | -0.986815498 | 0.323733095 | 0.771161793 |
| 0.342232167 | 0.986784376 | 0.323748355 | 0.771161793 |
| 0.423615195 | 0.986661106 | 0.323808803 | 0.77125684 |
| 0.805102365 | 0.986625638 | 0.323826197 | 0.77125684 |
| 0.335417948 | -0.986408977 | 0.323932462 | 0.771425923 |
| 0.438716768 | 0.986334237 | 0.323969124 | 0.771425923 |
| 0.493082723 | -0.986244275 | 0.324013258 | 0.771425923 |
| 0.515909952 | -0.98623046 | 0.324020035 | 0.771425923 |
| 0.307504502 | -0.986165061 | 0.324052121 | 0.771425923 |
| 0.260190609 | -0.98613618 | 0.324066292 | 0.771425923 |
| 0.226068973 | -0.986121097 | 0.324073692 | 0.771425923 |
| 0.091328275 | 0.986099253 | 0.32408441 | 0.771425923 |
| 0.191250507 | 0.986096095 | 0.324085959 | 0.771425923 |
| 0.451798884 | -0.98607509 | 0.324096266 | 0.771425923 |
| 0.788128783 | 0.98605546 | 0.324105898 | 0.771425923 |
| 2.51241717 | 0.985963701 | 0.324150925 | 0.771455968 |
| 0.329629798 | -0.985952403 | 0.32415647 | 0.771455968 |
| 0.087855738 | -0.985882104 | 0.32419097 | 0.771460662 |
| 0.53645378 | 0.985871057 | 0.324196391 | 0.771460662 |
| 1.056413036 | -0.985823194 | 0.324219882 | 0.771471409 |
| 0.324796413 | -0.985663249 | 0.32429839 | 0.771482992 |
| 1.550003999 | -0.985611742 | 0.324323674 | 0.771482992 |
| 1.710810691 | -0.985573817 | 0.324342292 | 0.771482992 |
| 0.429778543 | -0.985518808 | 0.324369298 | 0.771482992 |
| 0.179099579 | -0.985485181 | 0.324385807 | 0.771482992 |
| 0.165470307 | -0.985481465 | 0.324387631 | 0.771482992 |
| 0.10098889 | 0.985406021 | 0.324424674 | 0.771482992 |
| 0.521679893 | 0.985392145 | 0.324431486 | 0.771482992 |
| 0.789866921 | -0.985381135 | 0.324436893 | 0.771482992 |
| 0.345510894 | -0.985284297 | 0.324484444 | 0.771482992 |
| 1.519250686 | -0.985283661 | 0.324484756 | 0.771482992 |

| | | | |
| --- | --- | --- | --- |
| 0.445639905 | -0.985279773 | 0.324486666 | 0.771482992 |
| 3.242029759 | -0.985264749 | 0.324494043 | 0.771482992 |
| 0.066465759 | -0.985157171 | 0.324546875 | 0.771482992 |
| 0.500441934 | -0.985115308 | 0.324567435 | 0.771482992 |
| 0.750067849 | 0.985099921 | 0.324574992 | 0.771482992 |
| 0.109315659 | -0.985085356 | 0.324582146 | 0.771482992 |
| 0.213378384 | -0.9850706 | 0.324589394 | 0.771482992 |
| 0.097958578 | 0.985050867 | 0.324599086 | 0.771482992 |
| 0.065541554 | -0.985040355 | 0.324604249 | 0.771482992 |
| 0.471664942 | 0.984929433 | 0.324658735 | 0.771567386 |
| 1.515886451 | -0.984849317 | 0.324698092 | 0.771594872 |
| 0.15301606 | 0.984800768 | 0.324721943 | 0.771594872 |
| 1.082492212 | -0.98479 | 0.324727234 | 0.771594872 |
| 0.718407854 | -0.984679017 | 0.324781763 | 0.771679342 |
| 0.209040681 | -0.984628652 | 0.324806511 | 0.771693047 |
| 0.209311871 | 0.984565915 | 0.324837339 | 0.771721195 |
| 0.172885645 | -0.984403323 | 0.324917245 | 0.771865927 |
| 0.622677592 | 0.984284988 | 0.324975408 | 0.77195142 |
| 0.430212255 | -0.984169116 | 0.325032368 | 0.77195142 |
| 0.114134354 | 0.984130007 | 0.325051595 | 0.77195142 |
| 1.051965118 | -0.984107303 | 0.325062757 | 0.77195142 |
| 0.331416306 | 0.984092652 | 0.32506996 | 0.77195142 |
| 0.17672142 | -0.984077856 | 0.325077234 | 0.77195142 |
| 0.76237789 | 0.984059745 | 0.325086138 | 0.77195142 |
| 2.002056655 | -0.98400994 | 0.325110626 | 0.771964481 |
| 1.982311854 | -0.983950663 | 0.325139772 | 0.771988603 |
| 0.320900391 | 0.983889262 | 0.325169964 | 0.772015206 |
| 1.489058208 | 0.983636809 | 0.32529412 | 0.77226488 |
| 0.289702884 | -0.983400243 | 0.325410491 | 0.772477765 |
| 1.50437372 | 0.983377275 | 0.325421791 | 0.772477765 |
| 0.3716579 | -0.983275068 | 0.325472077 | 0.7725504 |
| 0.180814645 | -0.983213158 | 0.32550254 | 0.7725504 |
| 2.560678206 | -0.983185854 | 0.325515976 | 0.7725504 |
| 1.082962978 | 0.983066363 | 0.325574778 | 0.7725504 |
| 1.106408077 | -0.983045894 | 0.325584852 | 0.7725504 |
| 0.539592018 | 0.983045791 | 0.325584902 | 0.7725504 |
| 0.375287436 | 0.983044784 | 0.325585398 | 0.7725504 |
| 1.177416606 | 0.98281755 | 0.325697243 | 0.772725924 |
| 0.252037439 | 0.982817267 | 0.325697382 | 0.772725924 |
| 0.255143891 | 0.982733857 | 0.325738443 | 0.772778248 |
| 0.087541832 | 0.982640927 | 0.325784194 | 0.772841692 |
| 0.324649317 | -0.982594206 | 0.325807197 | 0.772844261 |
| 0.404953505 | 0.982561514 | 0.325823294 | 0.772844261 |
| 1.57440822 | 0.982493213 | 0.325856925 | 0.772878944 |
| 2.514583854 | 0.982371359 | 0.325916931 | 0.772976176 |

| | | | |
|---|---|---|---|
| 1.117648488 | 0.982307933 | 0.325948167 | 0.773005168 |
| 0.545563617 | 0.982203751 | 0.32599948 | 0.773081765 |
| 0.198013375 | 0.982152415 | 0.326024766 | 0.773093274 |
| 0.424224551 | -0.982116693 | 0.326042362 | 0.773093274 |
| 0.523886361 | 0.982059068 | 0.326070749 | 0.773115495 |
| 2.567578884 | 0.981922228 | 0.326138164 | 0.7732285 |
| 0.760196183 | -0.981885122 | 0.326156446 | 0.7732285 |
| 0.252396084 | -0.981760594 | 0.326217806 | 0.773317779 |
| 0.431509979 | -0.981713586 | 0.32624097 | 0.773317779 |
| 0.382901941 | -0.981655827 | 0.326269434 | 0.773317779 |
| 3.204799894 | -0.981639274 | 0.326277592 | 0.773317779 |
| 2.488257729 | -0.98161571 | 0.326289205 | 0.773317779 |
| 0.193525026 | -0.9815168 | 0.326337954 | 0.773352787 |
| 0.718859434 | -0.981508554 | 0.326342018 | 0.773352787 |
| 0.422797736 | 0.98144702 | 0.326372348 | 0.773379586 |
| 0.27214745 | -0.981361655 | 0.326414429 | 0.773391613 |
| 0.514565897 | -0.981327116 | 0.326431455 | 0.773391613 |
| 0.343549036 | -0.981320961 | 0.326434489 | 0.773391613 |
| 0.462697352 | 0.981141623 | 0.326522907 | 0.773556016 |
| 0.524741439 | -0.981062978 | 0.326561686 | 0.773602809 |
| 0.152854598 | -0.980814966 | 0.326683997 | 0.773847467 |
| 3.224544285 | -0.980742274 | 0.326719851 | 0.773887312 |
| 0.387947338 | 0.98058461 | 0.326797626 | 0.773987708 |
| 1.571945283 | -0.98054791 | 0.326815733 | 0.773987708 |
| 0.509418239 | -0.980540586 | 0.326819346 | 0.773987708 |
| 0.134605452 | 0.980391783 | 0.326892764 | 0.774116489 |
| 0.951224883 | -0.980211632 | 0.326981664 | 0.774281916 |
| 0.245945659 | -0.980149655 | 0.327012251 | 0.774309249 |
| 0.284456321 | -0.980043022 | 0.327064883 | 0.774388773 |
| 0.206922863 | -0.979884691 | 0.327143041 | 0.7745095 |
| 0.149349463 | 0.979862551 | 0.327153971 | 0.7745095 |
| 0.196615084 | 0.979796142 | 0.327186757 | 0.774542018 |
| 0.428458292 | -0.979638611 | 0.327264539 | 0.774681044 |
| 0.281963065 | -0.979532934 | 0.327316724 | 0.77473512 |
| 0.380910904 | 0.979515178 | 0.327325493 | 0.77473512 |
| 0.17947311 | -0.979463726 | 0.327350903 | 0.774750161 |
| 0.468497263 | -0.979386754 | 0.327388919 | 0.774795034 |
| 0.15616066 | -0.979333425 | 0.32741526 | 0.774799991 |
| 0.993205774 | -0.979225887 | 0.32746838 | 0.774799991 |
| 0.184622717 | -0.979220897 | 0.327470846 | 0.774799991 |
| 0.286257549 | -0.979169989 | 0.327495995 | 0.774799991 |
| 0.076285563 | -0.979148969 | 0.327506379 | 0.774799991 |
| 0.368872201 | 0.979111671 | 0.327524805 | 0.774799991 |
| 0.530060909 | -0.979098111 | 0.327531505 | 0.774799991 |
| 0.433552972 | 0.979039968 | 0.327560231 | 0.774799991 |

| | | | |
|---:|---:|---:|---:|
| 0.078304397 | -0.978958885 | 0.327600295 | 0.774799991 |
| 2.58710665 | -0.97888255 | 0.327638015 | 0.774799991 |
| 0.333203775 | 0.978842916 | 0.327657601 | 0.774799991 |
| 0.3242726 | -0.97883274 | 0.32766263 | 0.774799991 |
| 2.616795081 | -0.978830803 | 0.327663587 | 0.774799991 |
| 0.29493157 | -0.978816907 | 0.327670454 | 0.774799991 |
| 0.441487548 | 0.978803941 | 0.327676862 | 0.774799991 |
| 2.020079915 | 0.978622911 | 0.327766335 | 0.774966482 |
| 2.535237913 | -0.978416016 | 0.32786861 | 0.775163223 |
| 0.32014677 | -0.978250884 | 0.327950255 | 0.775229155 |
| 0.13502948 | -0.978234258 | 0.327958477 | 0.775229155 |
| 0.220879697 | -0.978195311 | 0.327977735 | 0.775229155 |
| 1.594980094 | -0.9781673 | 0.327991586 | 0.775229155 |
| 0.32894251 | -0.978134696 | 0.328007709 | 0.775229155 |
| 0.416974165 | 0.978112709 | 0.328018583 | 0.775229155 |
| 0.692622099 | -0.97808969 | 0.328029967 | 0.775229155 |
| 0.268885466 | 0.977984261 | 0.328082109 | 0.775307316 |
| 0.067891085 | 0.977920195 | 0.328113796 | 0.775337134 |
| 0.430772744 | -0.977843048 | 0.328151956 | 0.77535962 |
| 0.728722015 | -0.977823851 | 0.328161453 | 0.77535962 |
| 0.458962774 | -0.977756107 | 0.328194965 | 0.77539374 |
| 0.163951534 | -0.977712064 | 0.328216753 | 0.77540016 |
| 0.670567293 | 0.977612537 | 0.328265994 | 0.77546656 |
| 3.244251833 | -0.977578156 | 0.328283005 | 0.77546656 |
| 0.291040244 | -0.977486088 | 0.328328562 | 0.775529115 |
| 1.058731909 | 0.977443143 | 0.328349813 | 0.775534256 |
| 1.134432349 | 0.977053754 | 0.328542541 | 0.775903248 |
| 2.03332021 | 0.977015795 | 0.328561333 | 0.775903248 |
| 0.116879635 | 0.977011843 | 0.328563289 | 0.775903248 |
| 0.236741145 | -0.976720213 | 0.328707685 | 0.776180522 |
| 0.396576281 | -0.976697599 | 0.328718884 | 0.776180522 |
| 0.280678444 | 0.976593125 | 0.328770624 | 0.776255462 |
| 1.156417434 | 0.976529273 | 0.328802249 | 0.776255462 |
| 1.597029688 | -0.976503423 | 0.328815052 | 0.776255462 |
| 0.2124141 | -0.976479319 | 0.328826991 | 0.776255462 |
| 0.632049007 | -0.976265467 | 0.328932928 | 0.776336779 |
| 0.288295537 | 0.976252842 | 0.328939183 | 0.776336779 |
| 0.24976809 | -0.97622962 | 0.328950688 | 0.776336779 |
| 1.994841144 | -0.976217873 | 0.328956508 | 0.776336779 |
| 1.938233552 | 0.976179515 | 0.328975513 | 0.776336779 |
| 0.537068759 | 0.97616672 | 0.328981852 | 0.776336779 |
| 0.699582676 | -0.976139987 | 0.328995098 | 0.776336779 |
| 0.334794514 | 0.976073071 | 0.329028255 | 0.776357718 |
| 0.437269503 | 0.976041427 | 0.329043935 | 0.776357718 |
| 0.650687585 | -0.976006474 | 0.329061256 | 0.776357718 |

| | | | |
|---|---|---|---|
| 1.996951807 | -0.975945385 | 0.32909153 | 0.776379604 |
| 0.480095707 | 0.975910691 | 0.329108723 | 0.776379604 |
| 0.735880712 | -0.975709982 | 0.329208204 | 0.776485264 |
| 0.579590332 | 0.975709932 | 0.329208229 | 0.776485264 |
| 0.677984447 | -0.975647559 | 0.329239148 | 0.776485264 |
| 0.381609297 | -0.9756046 | 0.329260444 | 0.776485264 |
| 0.14243037 | 0.975597614 | 0.329263908 | 0.776485264 |
| 0.349970765 | 0.975589155 | 0.329268101 | 0.776485264 |
| 0.634488289 | -0.975425065 | 0.329349456 | 0.776632071 |
| 0.167045656 | -0.97520236 | 0.329459892 | 0.776801866 |
| 0.311844965 | -0.975162457 | 0.329479681 | 0.776801866 |
| 0.287672073 | -0.975150296 | 0.329485713 | 0.776801866 |
| 0.651307191 | -0.975125755 | 0.329497884 | 0.776801866 |
| 0.706383989 | -0.975044019 | 0.329538425 | 0.776852398 |
| 0.244454183 | -0.974993947 | 0.329563263 | 0.776865905 |
| 0.45644689 | 0.974900923 | 0.329609408 | 0.776929638 |
| 0.155840103 | -0.974857545 | 0.329630928 | 0.77693532 |
| 0.266382917 | -0.974722184 | 0.329698086 | 0.777032234 |
| 0.147937207 | -0.97469763 | 0.329710269 | 0.777032234 |
| 0.171131628 | 0.974643587 | 0.329737085 | 0.777050391 |
| 0.50821488 | -0.97449378 | 0.329811426 | 0.77717465 |
| 0.47396013 | 0.974445831 | 0.329835223 | 0.77717465 |
| 0.242692575 | -0.974408093 | 0.329853953 | 0.77717465 |
| 0.186080707 | 0.97438327 | 0.329866273 | 0.77717465 |
| 0.352725054 | -0.974304361 | 0.32990544 | 0.77722189 |
| 0.288613375 | -0.974244366 | 0.329935221 | 0.777247013 |
| 0.096148879 | -0.97414576 | 0.329984171 | 0.777275258 |
| 0.255701823 | 0.974090837 | 0.330011439 | 0.777275258 |
| 0.377992792 | -0.974014592 | 0.330049294 | 0.777275258 |
| 0.380259231 | 0.973962892 | 0.330074964 | 0.777275258 |
| 0.380259231 | 0.973962892 | 0.330074964 | 0.777275258 |
| 0.380259231 | 0.973962892 | 0.330074964 | 0.777275258 |
| 0.107128011 | -0.973950673 | 0.330081032 | 0.777275258 |
| 0.458882431 | 0.97390662 | 0.330102907 | 0.77728175 |
| 0.392220271 | 0.973765549 | 0.330172962 | 0.777401686 |
| 2.003514525 | -0.973721704 | 0.330194738 | 0.777407936 |
| 0.13723966 | -0.973649052 | 0.330230822 | 0.777447873 |
| 0.116486257 | -0.973594997 | 0.330257671 | 0.777466065 |
| 0.456175854 | 0.973304269 | 0.330402101 | 0.77767836 |
| 0.252106621 | -0.973253758 | 0.330427199 | 0.77767836 |
| 0.083830117 | -0.973118742 | 0.33049429 | 0.77767836 |
| 1.331161093 | 0.973099342 | 0.330503931 | 0.77767836 |
| 0.118382944 | -0.97309445 | 0.330506362 | 0.77767836 |
| 1.376905189 | 0.973026729 | 0.330540018 | 0.77767836 |
| 0.41905269 | -0.973016001 | 0.33054535 | 0.77767836 |

| | | | |
|---|---|---|---|
| 0.350648096 | -0.972990654 | 0.330557947 | 0.77767836 |
| 0.137523132 | -0.972960715 | 0.330572827 | 0.77767836 |
| 0.118042516 | -0.972927884 | 0.330589146 | 0.77767836 |
| 2.076906036 | 0.972918266 | 0.330593926 | 0.77767836 |
| 1.473635976 | -0.972913073 | 0.330596507 | 0.77767836 |
| 1.473635976 | -0.972913073 | 0.330596507 | 0.77767836 |
| 0.200675912 | 0.972813529 | 0.330645987 | 0.777749757 |
| 1.602751628 | -0.972713381 | 0.330695773 | 0.777819498 |
| 0.907013463 | -0.972676923 | 0.330713898 | 0.777819498 |
| 0.130763592 | 0.972595613 | 0.330754324 | 0.77786958 |
| 0.710962565 | -0.972511147 | 0.330796322 | 0.777923354 |
| 0.255610869 | -0.972427524 | 0.330837905 | 0.77792787 |
| 1.594045986 | -0.972399712 | 0.330851735 | 0.77792787 |
| 0.251803954 | 0.97238896 | 0.330857082 | 0.77792787 |
| 0.13268841 | -0.97235338 | 0.330874776 | 0.77792787 |
| 2.560324676 | 0.972233907 | 0.330934196 | 0.777972357 |
| 0.302713608 | 0.972205518 | 0.330948316 | 0.777972357 |
| 0.719897194 | 0.972199918 | 0.330951102 | 0.777972357 |
| 0.423748442 | -0.97204578 | 0.331027774 | 0.778107605 |
| 0.32648445 | -0.971983601 | 0.331058707 | 0.778135328 |
| 0.512894559 | -0.971932873 | 0.331083945 | 0.778149663 |
| 0.322274581 | -0.9716576 | 0.331220917 | 0.778426592 |
| 0.236676524 | 0.971600174 | 0.331249496 | 0.778448761 |
| 0.329490756 | -0.971553843 | 0.331272554 | 0.778457954 |
| 0.763418676 | 0.971491895 | 0.331303387 | 0.778484751 |
| 2.58908686 | -0.971453994 | 0.331322252 | 0.778484751 |
| 0.090781863 | 0.971349793 | 0.331374121 | 0.77856163 |
| 0.375543836 | -0.971080618 | 0.331508135 | 0.778831489 |
| 0.23427593 | -0.971041903 | 0.331527413 | 0.778831776 |
| 0.348744062 | 0.970976334 | 0.331560064 | 0.778863478 |
| 2.548834982 | -0.970847567 | 0.331624191 | 0.778957107 |
| 2.524350948 | 0.970803725 | 0.331646027 | 0.778957107 |
| 0.476396995 | -0.970698198 | 0.331698589 | 0.778957107 |
| 2.600211448 | 0.970670272 | 0.3317125 | 0.778957107 |
| 0.162132866 | 0.97053839 | 0.331778199 | 0.778957107 |
| 1.177462026 | 0.970534204 | 0.331780285 | 0.778957107 |
| 0.305504562 | -0.970526173 | 0.331784285 | 0.778957107 |
| 0.662914313 | 0.970499896 | 0.331797377 | 0.778957107 |
| 1.619164976 | -0.970468772 | 0.331812883 | 0.778957107 |
| 1.663797742 | 0.970468755 | 0.331812892 | 0.778957107 |
| 0.819804797 | -0.97041212 | 0.33184111 | 0.778957107 |
| 0.693291375 | -0.970367393 | 0.331863396 | 0.778957107 |
| 0.210132188 | 0.970362232 | 0.331865967 | 0.778957107 |
| 1.158648235 | 0.970344463 | 0.331874821 | 0.778957107 |
| 1.04494105 | 0.970319414 | 0.331887303 | 0.778957107 |

| | | | |
|---|---|---|---|
| 0.636067516 | -0.970212687 | 0.331940488 | 0.779021182 |
| 1.490132417 | -0.970095163 | 0.33199906 | 0.779021182 |
| 0.146534714 | -0.970084585 | 0.332004332 | 0.779021182 |
| 0.093898298 | 0.970078125 | 0.332007552 | 0.779021182 |
| 0.755035874 | -0.970045714 | 0.332023706 | 0.779021182 |
| 0.080135115 | 0.970033959 | 0.332029565 | 0.779021182 |
| 0.456611843 | 0.969991107 | 0.332050925 | 0.779026341 |
| 0.347717785 | 0.969870007 | 0.332111292 | 0.779095323 |
| 1.143195191 | -0.969855244 | 0.332118652 | 0.779095323 |
| 1.172391421 | -0.969637521 | 0.332227203 | 0.779305004 |
| 0.300818082 | 0.969525303 | 0.332283162 | 0.779350935 |
| 1.084878118 | -0.969486977 | 0.332302275 | 0.779350935 |
| 0.389388632 | -0.969482937 | 0.33230429 | 0.779350935 |
| 2.501966118 | -0.969390151 | 0.332350565 | 0.779400658 |
| 0.395845982 | -0.969363553 | 0.33236383 | 0.779400658 |
| 0.268539183 | -0.969305984 | 0.332392544 | 0.779423039 |
| 0.315258682 | -0.969266418 | 0.33241228 | 0.779424365 |
| 0.197094642 | 0.969156095 | 0.332467313 | 0.779447899 |
| 0.115035534 | -0.969140752 | 0.332474967 | 0.779447899 |
| 0.475338304 | 0.969131005 | 0.33247983 | 0.779447899 |
| 0.907782967 | 0.968980705 | 0.332554816 | 0.779578743 |
| 0.288337777 | 0.968848206 | 0.33262093 | 0.779688774 |
| 0.492066931 | 0.968805263 | 0.33264236 | 0.779694055 |
| 0.143220792 | 0.968764487 | 0.332662709 | 0.779696802 |
| 1.995907824 | -0.968640089 | 0.332724794 | 0.779715549 |
| 0.176711382 | 0.968638771 | 0.332725452 | 0.779715549 |
| 1.252764805 | -0.968633185 | 0.33272824 | 0.779715549 |
| 0.135841991 | 0.968505043 | 0.332792202 | 0.779761503 |
| 1.071905616 | -0.96845692 | 0.332816224 | 0.779761503 |
| 1.961350687 | 0.968450348 | 0.332819505 | 0.779761503 |
| 0.193819695 | -0.968440213 | 0.332824564 | 0.779761503 |
| 0.708603787 | 0.968337565 | 0.33287581 | 0.779801079 |
| 0.233427768 | 0.968329542 | 0.332879815 | 0.779801079 |
| 0.306817981 | -0.968212049 | 0.332938478 | 0.779872975 |
| 0.223182041 | 0.968098379 | 0.332995239 | 0.779872975 |
| 0.165422531 | 0.968076264 | 0.333006283 | 0.779872975 |
| 0.569031269 | -0.96807617 | 0.33300633 | 0.779872975 |
| 0.310211946 | -0.968076005 | 0.333006413 | 0.779872975 |
| 0.618270996 | 0.968003564 | 0.33304259 | 0.779895607 |
| 1.441589987 | 0.967979836 | 0.33305444 | 0.779895607 |
| 0.224865063 | -0.967851144 | 0.333118717 | 0.780001198 |
| 0.388128773 | 0.967695406 | 0.333196513 | 0.780079809 |
| 1.39906174 | 0.967664339 | 0.333212034 | 0.780079809 |
| 0.204089539 | -0.967663588 | 0.333212409 | 0.780079809 |
| 0.54786728 | -0.967630307 | 0.333229036 | 0.780079809 |

| | | | |
|---|---|---|---|
| 0.261756034 | -0.967582374 | 0.333252984 | 0.780090956 |
| 0.544394969 | 0.96753738 | 0.333275464 | 0.780098666 |
| 3.220822634 | -0.967448296 | 0.333319977 | 0.780157942 |
| 0.085393652 | -0.967341831 | 0.333373178 | 0.780217147 |
| 1.04518057 | -0.967319608 | 0.333384284 | 0.780217147 |
| 0.772861416 | -0.967247787 | 0.333420178 | 0.780217147 |
| 0.393310865 | 0.967237392 | 0.333425373 | 0.780217147 |
| 0.096826644 | 0.967205686 | 0.33344122 | 0.780217147 |
| 0.257416743 | -0.96714054 | 0.333473782 | 0.780248433 |
| 0.133599025 | -0.967058819 | 0.333514631 | 0.780269716 |
| 1.207460242 | -0.967045557 | 0.33352126 | 0.780269716 |
| 0.153071083 | 0.966996406 | 0.33354583 | 0.7802823 |
| 0.422568655 | -0.96691158 | 0.333588237 | 0.780283474 |
| 0.422568655 | -0.96691158 | 0.333588237 | 0.780283474 |
| 1.051611337 | -0.966880238 | 0.333603907 | 0.780283474 |
| 1.546912016 | 0.966758585 | 0.333664732 | 0.780343248 |
| 2.526565713 | 0.966741011 | 0.33367352 | 0.780343248 |
| 0.312744087 | 0.966713971 | 0.333687041 | 0.780343248 |
| 0.74384919 | -0.966385569 | 0.333851282 | 0.780598557 |
| 0.248902046 | -0.966381847 | 0.333853144 | 0.780598557 |
| 0.218717383 | -0.966332756 | 0.3338777 | 0.780598557 |
| 1.625154301 | -0.966310866 | 0.333888651 | 0.780598557 |
| 0.292473018 | 0.966303749 | 0.333892211 | 0.780598557 |
| 0.554426994 | -0.966236856 | 0.333925675 | 0.780598872 |
| 0.216431018 | 0.966180323 | 0.333953957 | 0.780598872 |
| 0.150019796 | 0.966109678 | 0.333989302 | 0.780598872 |
| 0.498387406 | 0.966101193 | 0.333993548 | 0.780598872 |
| 0.136393633 | -0.96607599 | 0.334006158 | 0.780598872 |
| 0.195647694 | -0.966044518 | 0.334021905 | 0.780598872 |
| 0.100367148 | 0.966034857 | 0.334026739 | 0.780598872 |
| 1.485290562 | 0.965973924 | 0.33405723 | 0.780625257 |
| 0.636193321 | -0.965861047 | 0.334113716 | 0.780700809 |
| 0.570203532 | 0.965803487 | 0.334142523 | 0.780700809 |
| 0.169835896 | -0.965793055 | 0.334147744 | 0.780700809 |
| 0.21709088 | 0.965755846 | 0.334166368 | 0.780700809 |
| 0.190160745 | 0.965637875 | 0.334225416 | 0.780780126 |
| 0.068300146 | 0.965611287 | 0.334238725 | 0.780780126 |
| 0.087162849 | 0.965571341 | 0.334258722 | 0.780781978 |
| 0.580510892 | 0.965381074 | 0.334353977 | 0.780926771 |
| 0.089879055 | 0.965370796 | 0.334359123 | 0.780926771 |
| 0.741519443 | -0.965276399 | 0.33440639 | 0.780939042 |
| 2.590974359 | 0.965275405 | 0.334406887 | 0.780939042 |
| 0.401743349 | 0.965245226 | 0.334422 | 0.780939042 |
| 0.099350252 | 0.965014301 | 0.334537649 | 0.781164238 |
| 1.524396398 | -0.964865721 | 0.334612073 | 0.781253267 |

| | | | |
| --- | --- | --- | --- |
| 1.225223518 | 0.96485472 | 0.334617584 | 0.781253267 |
| 0.298840575 | -0.964823105 | 0.334633421 | 0.781253267 |
| 0.320581687 | -0.964606417 | 0.334741984 | 0.781461851 |
| 0.327260837 | 0.964460066 | 0.33481532 | 0.781540375 |
| 0.505135427 | 0.96445735 | 0.334816681 | 0.781540375 |
| 2.005339033 | 0.964424214 | 0.334833287 | 0.781540375 |
| 0.385937316 | 0.964356067 | 0.33486744 | 0.781544032 |
| 0.137796784 | 0.964344378 | 0.334873299 | 0.781544032 |
| 0.19640287 | -0.964266069 | 0.334912548 | 0.781579069 |
| 0.205560997 | 0.964237719 | 0.334926758 | 0.781579069 |
| 0.119374474 | 0.964172053 | 0.334959673 | 0.781611019 |
| 0.380296117 | -0.96401047 | 0.335040677 | 0.781755169 |
| 1.130956489 | 0.963891559 | 0.335100296 | 0.781812265 |
| 0.179520693 | 0.963875527 | 0.335108335 | 0.781812265 |
| 0.205980443 | 0.963846612 | 0.335122833 | 0.781812265 |
| 0.618183229 | -0.963784608 | 0.335153925 | 0.781839938 |
| 0.181865019 | 0.963643623 | 0.335224628 | 0.781908358 |
| 0.124794964 | 0.963574704 | 0.335259194 | 0.781908358 |
| 0.181298963 | 0.96356562 | 0.33526375 | 0.781908358 |
| 2.50319789 | -0.963519606 | 0.33528683 | 0.781908358 |
| 1.034361422 | -0.963505522 | 0.335293895 | 0.781908358 |
| 0.683134727 | -0.963426962 | 0.335333301 | 0.781908358 |
| 0.483785685 | 0.963390464 | 0.33535161 | 0.781908358 |
| 0.54830126 | 0.963386887 | 0.335353405 | 0.781908358 |
| 0.103216167 | 0.963381041 | 0.335356337 | 0.781908358 |
| 0.564097764 | 0.963328394 | 0.335382748 | 0.781925098 |
| 0.118173548 | -0.963233161 | 0.335430527 | 0.781961198 |
| 0.744508777 | -0.963220863 | 0.335436698 | 0.781961198 |
| 0.285286514 | 0.963077225 | 0.33550877 | 0.781994336 |
| 2.617139797 | -0.963031312 | 0.33553181 | 0.781994336 |
| 0.41692603 | -0.963024361 | 0.335535298 | 0.781994336 |
| 2.051653541 | -0.962983378 | 0.335555865 | 0.781994336 |
| 0.38551735 | -0.962981375 | 0.33555687 | 0.781994336 |
| 3.246087575 | -0.962928959 | 0.335583176 | 0.781994336 |
| 1.978967508 | -0.962924234 | 0.335585547 | 0.781994336 |
| 0.306171656 | 0.962825686 | 0.335635008 | 0.782040669 |
| 0.266089825 | 0.962807971 | 0.3356439 | 0.782040669 |
| 0.175974711 | -0.962751079 | 0.335672456 | 0.782053431 |
| 0.205829028 | -0.962709703 | 0.335693226 | 0.782053431 |
| 0.139042613 | 0.962682101 | 0.335707082 | 0.782053431 |
| 2.036340246 | 0.962567929 | 0.335764399 | 0.782107612 |
| 0.657637076 | 0.962559138 | 0.335768812 | 0.782107612 |
| 1.162856305 | -0.962434378 | 0.335831452 | 0.782186066 |
| 1.973663992 | -0.962413237 | 0.335842067 | 0.782186066 |
| 0.926400164 | 0.962377109 | 0.335860208 | 0.782186066 |

| | | | |
|---|---|---|---|
| 2.543174715 | -0.962231993 | 0.335933082 | 0.782289223 |
| 0.743970195 | -0.962194816 | 0.335951753 | 0.782289223 |
| 0.082152659 | -0.962173966 | 0.335962224 | 0.782289223 |
| 0.481600103 | -0.962042739 | 0.336028136 | 0.782356769 |
| 0.666190896 | 0.96203959 | 0.336029717 | 0.782356769 |
| 0.255311389 | 0.961920031 | 0.336089776 | 0.782451792 |
| 0.180486268 | 0.961839063 | 0.336130453 | 0.782472914 |
| 0.16557274 | 0.961825357 | 0.336137339 | 0.782472914 |
| 0.797052716 | 0.961706749 | 0.336196931 | 0.782566831 |
| 0.186472622 | 0.961544408 | 0.336278508 | 0.782679174 |
| 0.237980125 | -0.961534086 | 0.336283696 | 0.782679174 |
| 0.431977269 | 0.961361083 | 0.336370645 | 0.782836731 |
| 0.242580999 | -0.961237942 | 0.336432543 | 0.78288298 |
| 1.237966339 | -0.961226896 | 0.336438096 | 0.78288298 |
| 0.61696969 | -0.961190495 | 0.336456395 | 0.78288298 |
| 0.3268336 | 0.961117393 | 0.336493145 | 0.78288298 |
| 0.238013598 | 0.961107312 | 0.336498214 | 0.78288298 |
| 0.564563826 | -0.961091726 | 0.336506049 | 0.78288298 |
| 2.546086683 | 0.960971752 | 0.336566371 | 0.782978516 |
| 2.501753632 | -0.960869371 | 0.336617853 | 0.782990509 |
| 0.36838039 | 0.96085001 | 0.336627589 | 0.782990509 |
| 0.126576611 | 0.960846607 | 0.3366293 | 0.782990509 |
| 1.987035326 | -0.960735979 | 0.336684936 | 0.783075118 |
| 0.953091117 | -0.960671828 | 0.336717201 | 0.783098348 |
| 0.422979908 | -0.960639531 | 0.336733445 | 0.783098348 |
| 0.358664563 | -0.96056044 | 0.336773228 | 0.783127831 |
| 0.434233041 | -0.960537742 | 0.336784646 | 0.783127831 |
| 0.133228745 | 0.960490589 | 0.336808365 | 0.783138197 |
| 0.444320695 | 0.960375126 | 0.336866452 | 0.783228468 |
| 0.208201586 | -0.960331687 | 0.336888307 | 0.783234492 |
| 0.524575989 | 0.960290053 | 0.336909255 | 0.783238406 |
| 0.151152655 | 0.960219212 | 0.3369449 | 0.783276486 |
| 1.021441499 | -0.960177267 | 0.336966006 | 0.783280766 |
| 0.919034902 | 0.95997317 | 0.337068718 | 0.783361186 |
| 0.276403049 | -0.959961046 | 0.337074821 | 0.783361186 |
| 2.015507668 | -0.959954995 | 0.337077866 | 0.783361186 |
| 1.231286734 | -0.959888337 | 0.337111417 | 0.783361186 |
| 0.326448425 | 0.959859671 | 0.337125845 | 0.783361186 |
| 1.650392614 | 0.95982903 | 0.337141269 | 0.783361186 |
| 0.668069163 | 0.95980856 | 0.337151573 | 0.783361186 |
| 0.118780761 | 0.95974705 | 0.337182537 | 0.783361186 |
| 0.629982949 | -0.959733833 | 0.337189191 | 0.783361186 |
| 0.147627659 | -0.959697355 | 0.337207555 | 0.783361186 |
| 0.377348593 | -0.959687452 | 0.33721254 | 0.783361186 |
| 0.481374571 | -0.959639707 | 0.337236578 | 0.783372267 |

| | | | |
|---|---|---|---|
| 0.097780122 | 0.959557107 | 0.337278166 | 0.783424112 |
| 2.525569128 | 0.959363543 | 0.337375634 | 0.783584198 |
| 0.544257578 | -0.959343693 | 0.337385631 | 0.783584198 |
| 2.563659466 | -0.959247108 | 0.337434274 | 0.783652408 |
| 0.767926637 | -0.959178848 | 0.337468654 | 0.783687488 |
| 0.171700176 | -0.959105808 | 0.337505445 | 0.783728161 |
| 0.405299482 | 0.958915074 | 0.33760153 | 0.783906511 |
| 0.320850723 | -0.958818952 | 0.33764996 | 0.783947231 |
| 1.989523763 | 0.95880373 | 0.33765763 | 0.783947231 |
| 0.492215936 | 0.958757554 | 0.337680897 | 0.783956484 |
| 1.999781919 | -0.958712309 | 0.337703696 | 0.783957548 |
| 0.641135017 | 0.958680116 | 0.337719919 | 0.783957548 |
| 0.343677449 | 0.958560361 | 0.33778027 | 0.784052878 |
| 0.384109888 | 0.95851234 | 0.337804472 | 0.784064293 |
| 1.486306182 | -0.958390328 | 0.33786597 | 0.784162269 |
| 0.120016269 | 0.958220702 | 0.33795148 | 0.784315959 |
| 1.959102596 | -0.95809649 | 0.338014105 | 0.784416523 |
| 0.259546031 | -0.957878468 | 0.338124045 | 0.784486355 |
| 1.062116498 | -0.957854289 | 0.338136239 | 0.784486355 |
| 0.397175894 | 0.957787549 | 0.338169899 | 0.784486355 |
| 1.210383466 | -0.957745223 | 0.338191247 | 0.784486355 |
| 0.567932741 | 0.957739938 | 0.338193913 | 0.784486355 |
| 0.476989083 | -0.9577299 | 0.338198975 | 0.784486355 |
| 1.083127814 | 0.957717192 | 0.338205385 | 0.784486355 |
| 0.248271308 | -0.957710498 | 0.338208761 | 0.784486355 |
| 0.469726004 | -0.957692481 | 0.338217849 | 0.784486355 |
| 0.778775707 | -0.957636553 | 0.338246061 | 0.784507035 |
| 0.188112627 | 0.957582102 | 0.338273528 | 0.784508362 |
| 0.591359371 | 0.957558918 | 0.338285223 | 0.784508362 |
| 2.578877621 | 0.957389264 | 0.338370815 | 0.7846621 |
| 0.656513736 | -0.957218043 | 0.338457212 | 0.784810035 |
| 0.227729063 | -0.957186332 | 0.338473215 | 0.784810035 |
| 0.550861193 | -0.957015616 | 0.338559373 | 0.784944328 |
| 1.992382863 | 0.956957622 | 0.338588645 | 0.784944328 |
| 0.604612817 | -0.956934726 | 0.338600202 | 0.784944328 |
| 0.291009566 | -0.956893967 | 0.338620776 | 0.784944328 |
| 0.6016765 | -0.956876982 | 0.338629351 | 0.784944328 |
| 2.59463271 | -0.956821141 | 0.33865754 | 0.784944328 |
| 0.081082495 | -0.956803838 | 0.338666275 | 0.784944328 |
| 0.241773051 | -0.956746618 | 0.338695162 | 0.784946839 |
| 0.126684569 | -0.956725209 | 0.33870597 | 0.784946839 |
| 0.099231406 | -0.956565943 | 0.338786386 | 0.784971959 |
| 0.735665428 | -0.956560902 | 0.338788931 | 0.784971959 |
| 2.04700436 | 0.956553893 | 0.33879247 | 0.784971959 |
| 1.470079611 | -0.956493267 | 0.338823085 | 0.784971959 |

| | | | |
|---|---|---|---|
| 0.451013987 | 0.956476578 | 0.338831512 | 0.784971959 |
| 0.361317114 | 0.956474325 | 0.33883265 | 0.784971959 |
| 0.136645603 | 0.956402694 | 0.338868824 | 0.785011033 |
| 0.553845832 | -0.956294045 | 0.338923697 | 0.785022173 |
| 0.319427484 | 0.956234653 | 0.338953696 | 0.785022173 |
| 0.613943223 | -0.956234287 | 0.338953881 | 0.785022173 |
| 0.550710619 | -0.956209206 | 0.33896655 | 0.785022173 |
| 1.241231315 | 0.956202035 | 0.338970172 | 0.785022173 |
| 0.072039034 | -0.956136107 | 0.339003475 | 0.7850322 |
| 0.382578138 | 0.956117017 | 0.339013118 | 0.7850322 |
| 1.064832664 | 0.956066836 | 0.339038468 | 0.78504619 |
| 0.284045234 | -0.955962112 | 0.339091377 | 0.785123986 |
| 0.254909375 | 0.955891058 | 0.339127277 | 0.785141397 |
| 0.601815465 | 0.955846692 | 0.339149695 | 0.785141397 |
| 1.99738464 | 0.955780592 | 0.339183096 | 0.785141397 |
| 0.181496495 | 0.955764676 | 0.339191138 | 0.785141397 |
| 0.162977741 | -0.955747271 | 0.339199934 | 0.785141397 |
| 0.719983795 | 0.955661757 | 0.33924315 | 0.785141397 |
| 0.141115845 | -0.955634557 | 0.339256896 | 0.785141397 |
| 0.119378595 | -0.955633875 | 0.339257241 | 0.785141397 |
| 0.632193618 | 0.955603299 | 0.339272694 | 0.785141397 |
| 0.366190226 | -0.955539351 | 0.339305015 | 0.785166448 |
| 0.284347145 | 0.955505233 | 0.33932226 | 0.785166448 |
| 0.236914728 | 0.955449686 | 0.339350338 | 0.785166448 |
| 0.590500616 | 0.955429058 | 0.339360765 | 0.785166448 |
| 0.2939629 | -0.955358472 | 0.339396447 | 0.785179496 |
| 1.619097797 | -0.955276527 | 0.339437875 | 0.785179496 |
| 0.078031921 | 0.955264444 | 0.339443984 | 0.785179496 |
| 2.043606364 | -0.955255477 | 0.339448517 | 0.785179496 |
| 0.254703507 | 0.955226903 | 0.339462964 | 0.785179496 |
| 0.187350037 | -0.95505009 | 0.339552367 | 0.785341609 |
| 1.005847733 | 0.954977154 | 0.33958925 | 0.785382238 |
| 0.389201869 | -0.954938063 | 0.339609019 | 0.785383284 |
| 0.261780838 | -0.954829784 | 0.339663783 | 0.785465254 |
| 0.239903751 | -0.954762982 | 0.339697571 | 0.785498712 |
| 0.186880799 | -0.954686459 | 0.33973628 | 0.785534393 |
| 0.480456582 | 0.954616768 | 0.339771534 | 0.785534393 |
| 0.880142189 | -0.954607717 | 0.339776113 | 0.785534393 |
| 0.101529143 | 0.954578316 | 0.339790987 | 0.785534393 |
| 0.396241964 | 0.954541517 | 0.339809605 | 0.785534393 |
| 0.975006798 | 0.954478756 | 0.339841358 | 0.785563132 |
| 1.50835335 | -0.954401076 | 0.339880662 | 0.785609321 |
| 0.270204278 | -0.95429559 | 0.33993404 | 0.785656669 |
| 0.201660198 | 0.954275119 | 0.339944399 | 0.785656669 |
| 0.297435596 | -0.954246035 | 0.339959117 | 0.785656669 |

| | | | |
|---|---|---|---|
| 0.10887009 | 0.954126189 | 0.340019771 | 0.78575218 |
| 0.677618223 | -0.954063344 | 0.340051579 | 0.785752334 |
| 2.612895458 | 0.954049692 | 0.34005849 | 0.785752334 |
| 0.513123484 | 0.953978702 | 0.340094423 | 0.785771563 |
| 0.154036569 | 0.953916937 | 0.34012569 | 0.785771563 |
| 1.564756345 | -0.953876928 | 0.340145943 | 0.785771563 |
| 0.296619765 | 0.953826365 | 0.340171541 | 0.785771563 |
| 0.210162279 | 0.953810687 | 0.340179479 | 0.785771563 |
| 1.173023999 | 0.953804187 | 0.34018277 | 0.785771563 |
| 0.406815412 | -0.953682185 | 0.34024454 | 0.785833493 |
| 0.27955524 | -0.953623105 | 0.340274456 | 0.785833493 |
| 0.268900141 | 0.953570212 | 0.34030124 | 0.785833493 |
| 1.593829977 | -0.953562765 | 0.340305011 | 0.785833493 |
| 0.656352207 | -0.953560377 | 0.34030622 | 0.785833493 |
| 0.308584635 | 0.953513793 | 0.340329811 | 0.785843336 |
| 0.514962875 | -0.953464577 | 0.340354736 | 0.785856258 |
| 0.221471356 | 0.953398326 | 0.340388289 | 0.7858891 |
| 0.285763338 | -0.953249134 | 0.340463857 | 0.785994242 |
| 0.387639135 | 0.953224762 | 0.340476203 | 0.785994242 |
| 0.557570727 | -0.953193925 | 0.340491824 | 0.785994242 |
| 0.287133911 | 0.953072483 | 0.340553347 | 0.786091631 |
| 0.135668203 | -0.952905911 | 0.340637745 | 0.786241807 |
| 1.05472155 | 0.952597053 | 0.340794271 | 0.78655844 |
| 0.618314219 | 0.952511212 | 0.340837782 | 0.786608647 |
| 0.445585425 | 0.952438088 | 0.340874851 | 0.786608647 |
| 0.995188252 | -0.95243659 | 0.34087561 | 0.786608647 |
| 3.230646815 | -0.952401473 | 0.340893413 | 0.786608647 |
| 0.766767004 | -0.952239159 | 0.340975706 | 0.786753887 |
| 1.954093182 | 0.951948861 | 0.341122918 | 0.787022897 |
| 0.4652709 | -0.951928639 | 0.341133174 | 0.787022897 |
| 1.482203921 | 0.951894745 | 0.341150365 | 0.787022897 |
| 0.192839212 | -0.951698441 | 0.34124994 | 0.787180238 |
| 0.379042089 | 0.951683954 | 0.341257289 | 0.787180238 |
| 1.089576325 | 0.951629542 | 0.341284894 | 0.787199251 |
| 0.566631613 | 0.951582219 | 0.341308903 | 0.787209971 |
| 1.542270298 | -0.951519289 | 0.341340831 | 0.787234637 |
| 1.969913549 | 0.951484818 | 0.341358322 | 0.787234637 |
| 0.194934376 | 0.951278709 | 0.341462912 | 0.787382373 |
| 0.490433212 | -0.951238751 | 0.341483191 | 0.787382373 |
| 1.620560689 | -0.951224292 | 0.341490529 | 0.787382373 |
| 0.095096478 | 0.951205934 | 0.341499847 | 0.787382373 |
| 0.231169851 | -0.951096442 | 0.341555421 | 0.787433395 |
| 2.096483163 | 0.951077573 | 0.341564998 | 0.787433395 |
| 0.390723889 | 0.951020094 | 0.341594176 | 0.787433395 |
| 0.634850514 | -0.951001763 | 0.341603481 | 0.787433395 |

| | | | |
|---|---|---|---|
| 0.309420895 | 0.950971563 | 0.341618812 | 0.787433395 |
| 1.574131794 | 0.950835171 | 0.341688056 | 0.787514147 |
| 0.369548316 | 0.950826252 | 0.341692584 | 0.787514147 |
| 0.24784413 | -0.950750643 | 0.341730973 | 0.787528524 |
| 0.191394271 | 0.950737669 | 0.341737561 | 0.787528524 |
| 0.481187091 | 0.950623727 | 0.34179542 | 0.787596828 |
| 0.742803672 | -0.950584343 | 0.34181542 | 0.787596828 |
| 0.895992846 | -0.95056486 | 0.341825314 | 0.787596828 |
| 0.675914637 | 0.950449056 | 0.341884128 | 0.787687701 |
| 0.482755327 | -0.950367242 | 0.341925683 | 0.787702363 |
| 0.264904868 | -0.95033496 | 0.34194208 | 0.787702363 |
| 0.329896317 | -0.950321914 | 0.341948708 | 0.787702363 |
| 0.789876919 | -0.950264922 | 0.341977658 | 0.787702363 |
| 2.55242581 | -0.950245822 | 0.341987361 | 0.787702363 |
| 0.124353688 | -0.950184502 | 0.342018512 | 0.787729489 |
| 0.155763483 | -0.950084109 | 0.342069517 | 0.787787586 |
| 0.262184964 | 0.950055867 | 0.342083866 | 0.787787586 |
| 0.63377943 | 0.949964354 | 0.342130365 | 0.787787586 |
| 0.351172583 | -0.949889586 | 0.342168359 | 0.787787586 |
| 2.637296127 | 0.949887392 | 0.342169474 | 0.787787586 |
| 0.206850325 | -0.949874722 | 0.342175912 | 0.787787586 |
| 0.229931004 | 0.949867921 | 0.342179368 | 0.787787586 |
| 0.74407883 | 0.949512245 | 0.342360147 | 0.788123343 |
| 1.206668271 | -0.949463199 | 0.34238508 | 0.788123343 |
| 1.581443863 | -0.949424307 | 0.342404852 | 0.788123343 |
| 0.107185306 | 0.949349541 | 0.342442865 | 0.788123343 |
| 0.431109953 | -0.949300914 | 0.342467589 | 0.788123343 |
| 0.172901743 | 0.9492417 | 0.342497697 | 0.788123343 |
| 1.038001733 | -0.949217288 | 0.34251011 | 0.788123343 |
| 0.25337236 | -0.949204438 | 0.342516645 | 0.788123343 |
| 0.177755218 | -0.949164688 | 0.342536858 | 0.788123343 |
| 3.242173179 | -0.949154939 | 0.342541816 | 0.788123343 |
| 0.436804803 | 0.949130669 | 0.342554158 | 0.788123343 |
| 0.361204968 | -0.949087526 | 0.342576098 | 0.788123343 |
| 3.262998344 | 0.949085358 | 0.342577201 | 0.788123343 |
| 0.202024291 | -0.949030385 | 0.342605158 | 0.788143065 |
| 2.101105857 | 0.948788558 | 0.342728162 | 0.788372629 |
| 0.273630992 | -0.948757955 | 0.34274373 | 0.788372629 |
| 1.140389469 | -0.948673261 | 0.342786817 | 0.788427132 |
| 2.592047624 | 0.948489138 | 0.3428805 | 0.788597996 |
| 0.2531974 | -0.948382816 | 0.342934604 | 0.788677818 |
| 1.040409924 | 0.948256242 | 0.342999022 | 0.788699434 |
| 0.219837412 | 0.948254144 | 0.343000089 | 0.788699434 |
| 1.982467562 | 0.94825 | 0.343002199 | 0.788699434 |
| 1.18733507 | -0.94819464 | 0.343030375 | 0.788711619 |

| | | | |
|---|---|---|---|
| 2.01611474 | 0.948156395 | 0.343049842 | 0.788711619 |
| 0.427449083 | -0.94811877 | 0.343068994 | 0.788711619 |
| 0.75490641 | -0.948087144 | 0.343085093 | 0.788711619 |
| 0.285606277 | -0.94789747 | 0.343181653 | 0.788888995 |
| 0.22493242 | 0.947799047 | 0.343231766 | 0.788942233 |
| 0.203307596 | 0.947775763 | 0.343243622 | 0.788942233 |
| 1.562073132 | 0.947645901 | 0.343309751 | 0.789049623 |
| 1.010387698 | 0.947580628 | 0.343342992 | 0.789081418 |
| 1.996032392 | 0.947432056 | 0.343418663 | 0.789210717 |
| 0.185718106 | 0.947344739 | 0.343463141 | 0.789268319 |
| 0.331859081 | -0.947263508 | 0.343504521 | 0.789297789 |
| 0.405973578 | -0.947173808 | 0.343550219 | 0.789297789 |
| 1.978865595 | -0.947164894 | 0.343554761 | 0.789297789 |
| 0.641310235 | 0.947077562 | 0.343599257 | 0.789297789 |
| 0.580710866 | -0.947059602 | 0.343608408 | 0.789297789 |
| 0.238714586 | -0.947044404 | 0.343616153 | 0.789297789 |
| 0.080385381 | 0.947040679 | 0.34361805 | 0.789297789 |
| 0.404446099 | -0.946987345 | 0.343645228 | 0.789297789 |
| 1.130337454 | 0.946976639 | 0.343650683 | 0.789297789 |
| 1.025271801 | -0.946875006 | 0.343702475 | 0.789372154 |
| 0.148558629 | 0.946817103 | 0.343731985 | 0.789395337 |
| 0.327438042 | 0.946754613 | 0.343763834 | 0.78942389 |
| 0.423070066 | 0.94666122 | 0.343811438 | 0.789488616 |
| 0.444595391 | -0.946366042 | 0.343961919 | 0.789772226 |
| 0.940511308 | 0.94634275 | 0.343973795 | 0.789772226 |
| 1.949149507 | 0.946255305 | 0.344018384 | 0.789781007 |
| 1.522967638 | -0.946240546 | 0.34402591 | 0.789781007 |
| 0.936978376 | -0.946182764 | 0.344055376 | 0.789781007 |
| 0.600034056 | -0.946155243 | 0.34406941 | 0.789781007 |
| 0.635685118 | -0.946127128 | 0.344083749 | 0.789781007 |
| 0.615831178 | 0.94607597 | 0.344109839 | 0.789781007 |
| 0.491021772 | 0.94602636 | 0.344135141 | 0.789781007 |
| 1.54750818 | 0.946009477 | 0.344143752 | 0.789781007 |
| 0.445806315 | 0.945930988 | 0.344183787 | 0.789781007 |
| 2.604251625 | -0.945925819 | 0.344186423 | 0.789781007 |
| 2.595026846 | -0.945852156 | 0.344223999 | 0.789781007 |
| 0.21933376 | -0.945828728 | 0.344235951 | 0.789781007 |
| 1.657787417 | -0.945827734 | 0.344236457 | 0.789781007 |
| 0.353579352 | 0.945802031 | 0.34424957 | 0.789781007 |
| 0.652669947 | 0.945744124 | 0.344279111 | 0.789804215 |
| 0.349250983 | 0.945692961 | 0.344305214 | 0.789819532 |
| 0.623995565 | -0.945594982 | 0.344355205 | 0.789889643 |
| 0.746732161 | 0.945544651 | 0.344380886 | 0.789903987 |
| 0.270567768 | 0.945441654 | 0.344433445 | 0.78995359 |
| 2.026083798 | 0.945426124 | 0.34444137 | 0.78995359 |

| | | | |
|---|---|---|---|
| 2.587689319 | 0.945248886 | 0.344531827 | 0.790003511 |
| 0.398596597 | 0.945221438 | 0.344545837 | 0.790003511 |
| 0.630828387 | 0.945165475 | 0.344574403 | 0.790003511 |
| 0.555988462 | -0.945160934 | 0.344576721 | 0.790003511 |
| 0.18411367 | 0.945160111 | 0.34457714 | 0.790003511 |
| 0.265074514 | 0.945155058 | 0.34457972 | 0.790003511 |
| 0.294811064 | 0.945095741 | 0.344609999 | 0.790028382 |
| 0.624684081 | 0.945011898 | 0.344652802 | 0.790081959 |
| 0.406401095 | -0.944843456 | 0.344738803 | 0.790234551 |
| 0.185448968 | 0.944709645 | 0.344807132 | 0.790280127 |
| 0.48600444 | -0.944629895 | 0.344847859 | 0.790280127 |
| 0.229183688 | -0.94462524 | 0.344850237 | 0.790280127 |
| 2.056399029 | 0.944614186 | 0.344855882 | 0.790280127 |
| 0.160080003 | 0.944580317 | 0.344873179 | 0.790280127 |
| 0.702675511 | -0.944576149 | 0.344875309 | 0.790280127 |
| 1.557030888 | 0.944496313 | 0.344916085 | 0.790329024 |
| 0.184281979 | -0.944329242 | 0.345001427 | 0.790421725 |
| 0.845294882 | -0.944319046 | 0.345006636 | 0.790421725 |
| 0.135105261 | -0.944302939 | 0.345014864 | 0.790421725 |
| 0.424968826 | -0.943964122 | 0.345187983 | 0.790773777 |
| 0.319058561 | -0.943777996 | 0.345283107 | 0.790941809 |
| 0.246232075 | -0.943744479 | 0.345300239 | 0.790941809 |
| 0.227992191 | 0.943626382 | 0.345360606 | 0.790968345 |
| 2.504543663 | 0.943550825 | 0.345399232 | 0.790968345 |
| 3.223915626 | -0.943523435 | 0.345413234 | 0.790968345 |
| 0.10577678 | -0.9434824 | 0.345434213 | 0.790968345 |
| 0.424376515 | -0.94341724 | 0.345467528 | 0.790968345 |
| 1.205132134 | -0.943407293 | 0.345472614 | 0.790968345 |
| 0.347086573 | 0.943373279 | 0.345490006 | 0.790968345 |
| 3.241248614 | -0.943363605 | 0.345494952 | 0.790968345 |
| 0.120749692 | 0.943360147 | 0.345496721 | 0.790968345 |
| 0.575997957 | -0.943341284 | 0.345506366 | 0.790968345 |
| 2.518634238 | 0.943112115 | 0.34562356 | 0.79116455 |
| 0.134016649 | 0.94309759 | 0.345630989 | 0.79116455 |
| 0.168332607 | 0.943008809 | 0.345676397 | 0.791165386 |
| 0.294451307 | 0.943001465 | 0.345680154 | 0.791165386 |
| 0.128064057 | 0.942982741 | 0.345689731 | 0.791165386 |
| 0.11383562 | -0.942836114 | 0.345764737 | 0.791292506 |
| 0.243169266 | -0.942781229 | 0.345792815 | 0.791312223 |
| 0.418451598 | 0.942541209 | 0.345915624 | 0.791503313 |
| 0.355007716 | 0.942523143 | 0.345924868 | 0.791503313 |
| 0.254073952 | -0.942503889 | 0.345934721 | 0.791503313 |
| 0.394150018 | 0.942246929 | 0.346066232 | 0.791630014 |
| 0.202393353 | 0.942199487 | 0.346090516 | 0.791630014 |
| 0.259182158 | -0.942193712 | 0.346093473 | 0.791630014 |

| | | | |
|---|---|---|---|
| 3.237874961 | -0.94217803 | 0.3461015 | 0.791630014 |
| 0.265120452 | 0.942119785 | 0.346131316 | 0.791630014 |
| 0.162182766 | -0.942001147 | 0.346192053 | 0.791630014 |
| 0.535105484 | -0.941972974 | 0.346206477 | 0.791630014 |
| 0.100978804 | -0.941944277 | 0.34622117 | 0.791630014 |
| 0.10884942 | -0.941929645 | 0.346228661 | 0.791630014 |
| 0.213445858 | 0.941899171 | 0.346244265 | 0.791630014 |
| 0.34224819 | -0.941848645 | 0.346270136 | 0.791630014 |
| 2.020991478 | 0.941843745 | 0.346272645 | 0.791630014 |
| 0.330120034 | 0.94184137 | 0.346273861 | 0.791630014 |
| 2.5406517 | -0.94174408 | 0.346323681 | 0.791630014 |
| 2.019207615 | -0.941668912 | 0.346362176 | 0.791630014 |
| 0.328509224 | -0.941603275 | 0.346395792 | 0.791630014 |
| 1.119506487 | 0.941590648 | 0.34640226 | 0.791630014 |
| 0.115623641 | -0.941586579 | 0.346404344 | 0.791630014 |
| 1.096706088 | -0.941559044 | 0.346418447 | 0.791630014 |
| 1.096706088 | -0.941559044 | 0.346418447 | 0.791630014 |
| 1.096706088 | -0.941559044 | 0.346418447 | 0.791630014 |
| 1.096706088 | -0.941559044 | 0.346418447 | 0.791630014 |
| 0.378504862 | -0.941500689 | 0.346448336 | 0.791637264 |
| 1.112101541 | 0.941463747 | 0.346467259 | 0.791637264 |
| 2.579434159 | 0.941434528 | 0.346482226 | 0.791637264 |
| 0.36580027 | -0.941378644 | 0.346510854 | 0.791637264 |
| 1.119692404 | -0.941362795 | 0.346518973 | 0.791637264 |
| 2.55223091 | -0.941230738 | 0.346586628 | 0.791747338 |
| 0.48200759 | 0.941101094 | 0.346653055 | 0.791769564 |
| 1.065483028 | 0.941099307 | 0.34665397 | 0.791769564 |
| 0.47178596 | -0.941097729 | 0.346654779 | 0.791769564 |
| 0.787592354 | -0.940970849 | 0.346719798 | 0.791798506 |
| 0.367194664 | 0.940954603 | 0.346728124 | 0.791798506 |
| 0.288274418 | -0.940943427 | 0.346733851 | 0.791798506 |
| 0.082098079 | 0.940920993 | 0.346745349 | 0.791798506 |
| 0.553506066 | -0.940799762 | 0.346807483 | 0.791815673 |
| 0.163956564 | 0.940767552 | 0.346823993 | 0.791815673 |
| 1.600090832 | -0.940745392 | 0.346835351 | 0.791815673 |
| 0.310448049 | 0.940744889 | 0.346835609 | 0.791815673 |
| 0.651334768 | -0.940663202 | 0.346877482 | 0.791815673 |
| 0.212209477 | 0.940654451 | 0.346881968 | 0.791815673 |
| 0.548509218 | 0.940640359 | 0.346889192 | 0.791815673 |
| 0.083105022 | 0.940582019 | 0.3469191 | 0.791830342 |
| 0.532678591 | 0.940551845 | 0.346934569 | 0.791830342 |
| 0.304175761 | -0.940462967 | 0.346980137 | 0.791889891 |
| 1.536839612 | 0.940411214 | 0.347006672 | 0.791905999 |
| 0.194747478 | 0.940370151 | 0.347027728 | 0.7919096 |
| 1.133364163 | 0.940297572 | 0.347064944 | 0.791943428 |

| | | | |
|---|---|---|---|
| 1.004087013 | 0.940265273 | 0.347081508 | 0.791943428 |
| 1.164607669 | 0.940153449 | 0.347138856 | 0.792029832 |
| 0.181055876 | -0.940041959 | 0.347196039 | 0.792115848 |
| 0.544724104 | -0.939829869 | 0.347304835 | 0.792319604 |
| 0.1361094 | -0.939696467 | 0.347373278 | 0.792396632 |
| 0.135727599 | 0.939671036 | 0.347386326 | 0.792396632 |
| 0.588888769 | -0.939650103 | 0.347397067 | 0.792396632 |
| 1.153366672 | -0.939594843 | 0.347425422 | 0.792416853 |
| 0.357118142 | 0.939503044 | 0.34747253 | 0.792479841 |
| 0.220486379 | 0.939403341 | 0.347523698 | 0.792552083 |
| 0.277057773 | -0.939321963 | 0.347565466 | 0.792602878 |
| 0.577493069 | 0.939113996 | 0.347672219 | 0.79276043 |
| 0.155703092 | 0.938992626 | 0.347734531 | 0.79276043 |
| 0.206865739 | -0.938991529 | 0.347735093 | 0.79276043 |
| 0.620442723 | 0.938973614 | 0.347744291 | 0.79276043 |
| 0.11965893 | 0.938952512 | 0.347755127 | 0.79276043 |
| 2.044380078 | -0.938947555 | 0.347757671 | 0.79276043 |
| 0.181567677 | 0.938828468 | 0.34781882 | 0.79276043 |
| 0.320252996 | -0.938783925 | 0.347841694 | 0.79276043 |
| 0.612868559 | -0.938772107 | 0.347847763 | 0.79276043 |
| 0.469375308 | -0.938766049 | 0.347850874 | 0.79276043 |
| 0.379519408 | 0.938715326 | 0.347876922 | 0.79276043 |
| 0.402451354 | -0.938680823 | 0.347894642 | 0.79276043 |
| 0.411866804 | -0.938671412 | 0.347899475 | 0.79276043 |
| 1.070972006 | -0.93865573 | 0.34790753 | 0.79276043 |
| 2.592672544 | 0.938524175 | 0.347975099 | 0.792834975 |
| 0.466949841 | 0.938463126 | 0.348006458 | 0.792834975 |
| 0.489316178 | 0.938461215 | 0.34800744 | 0.792834975 |
| 0.373316075 | 0.938440181 | 0.348018245 | 0.792834975 |
| 0.204624773 | 0.938371852 | 0.348053346 | 0.792870515 |
| 0.378194048 | 0.938276064 | 0.348102557 | 0.792938191 |
| 2.533497552 | -0.938158338 | 0.348163045 | 0.792999196 |
| 0.121628177 | -0.938123366 | 0.348181015 | 0.792999196 |
| 0.601536178 | -0.938110063 | 0.348187851 | 0.792999196 |
| 0.22115862 | -0.937981873 | 0.348253726 | 0.793104799 |
| 0.551305403 | 0.937864817 | 0.348313886 | 0.793197377 |
| 3.237166156 | -0.937637384 | 0.348430793 | 0.793383146 |
| 0.283122129 | -0.937630194 | 0.348434489 | 0.793383146 |
| 1.379756715 | 0.937555607 | 0.348472834 | 0.793426023 |
| 0.372821562 | -0.937517453 | 0.34849245 | 0.793426254 |
| 1.072019127 | 0.937457933 | 0.348523053 | 0.793447576 |
| 0.510622146 | 0.937423328 | 0.348540846 | 0.793447576 |
| 0.645878277 | -0.937307849 | 0.348600226 | 0.793471791 |
| 1.251654128 | -0.937285225 | 0.348611861 | 0.793471791 |
| 0.500228377 | -0.937277892 | 0.348615632 | 0.793471791 |

| | | | |
|---|---|---|---|
| 0.944436189 | 0.937214681 | 0.348648139 | 0.793471791 |
| 0.151396747 | 0.937212888 | 0.348649062 | 0.793471791 |
| 1.023133457 | -0.937109332 | 0.348702322 | 0.79353325 |
| 0.371436756 | -0.937084486 | 0.348715101 | 0.79353325 |
| 0.179119628 | 0.936981857 | 0.348767891 | 0.79360896 |
| 1.051792969 | 0.93686982 | 0.348825525 | 0.793612459 |
| 0.317024767 | -0.936852637 | 0.348834365 | 0.793612459 |
| 0.476957979 | 0.936829548 | 0.348846244 | 0.793612459 |
| 0.262849315 | -0.936827095 | 0.348847505 | 0.793612459 |
| 0.53478896 | 0.936587192 | 0.348970943 | 0.793808212 |
| 0.680663754 | -0.936583971 | 0.3489726 | 0.793808212 |
| 0.864291163 | -0.936543994 | 0.348993173 | 0.793810596 |
| 2.53060578 | -0.936479476 | 0.349026375 | 0.793841707 |
| 0.307417264 | -0.936308306 | 0.349114473 | 0.793997664 |
| 1.126168216 | -0.93613533 | 0.349203514 | 0.79415575 |
| 1.505875821 | 0.935989348 | 0.349278672 | 0.794282244 |
| 0.217118831 | 0.935946905 | 0.349300525 | 0.794287515 |
| 0.447132636 | -0.935809278 | 0.349371393 | 0.794385521 |
| 1.165531765 | 0.935718604 | 0.349418089 | 0.794385521 |
| 0.295735644 | -0.935684743 | 0.349435528 | 0.794385521 |
| 0.31132315 | -0.935672331 | 0.349441921 | 0.794385521 |
| 1.897046748 | -0.935519836 | 0.349520466 | 0.794385521 |
| 0.167502403 | 0.935482985 | 0.349539448 | 0.794385521 |
| 0.627823366 | -0.935467296 | 0.34954753 | 0.794385521 |
| 0.425388566 | -0.935418693 | 0.349572567 | 0.794385521 |
| 0.218383789 | -0.935387594 | 0.349588588 | 0.794385521 |
| 1.241390122 | 0.935348837 | 0.349608555 | 0.794385521 |
| 0.476765293 | -0.935293168 | 0.349637235 | 0.794385521 |
| 0.411181066 | -0.935275637 | 0.349646268 | 0.794385521 |
| 0.344825413 | 0.935272384 | 0.349647943 | 0.794385521 |
| 0.063452499 | 0.935209473 | 0.349680357 | 0.794385521 |
| 0.87857549 | 0.935204737 | 0.349682798 | 0.794385521 |
| 0.598441115 | -0.935202579 | 0.34968391 | 0.794385521 |
| 2.605017811 | -0.935162618 | 0.3497045 | 0.794385521 |
| 1.547179503 | -0.93514525 | 0.349713449 | 0.794385521 |
| 0.253910914 | -0.935142529 | 0.349714851 | 0.794385521 |
| 0.976287619 | -0.935102375 | 0.349735543 | 0.79438814 |
| 0.137108985 | 0.934957266 | 0.349810323 | 0.794489244 |
| 0.67851739 | 0.934940165 | 0.349819137 | 0.794489244 |
| 0.297089092 | -0.934811849 | 0.349885272 | 0.79450932 |
| 1.147125438 | -0.934798856 | 0.349891969 | 0.79450932 |
| 0.296250423 | -0.934781167 | 0.349901087 | 0.79450932 |
| 2.502847077 | -0.934771362 | 0.349906141 | 0.79450932 |
| 1.139385222 | 0.934647502 | 0.34996999 | 0.794567558 |
| 0.201596498 | 0.934570769 | 0.350009549 | 0.794567558 |

| | | | |
|---|---|---|---|
| 3.23491019 | 0.934550569 | 0.350019963 | 0.794567558 |
| 2.562439533 | 0.934534231 | 0.350028387 | 0.794567558 |
| 0.083764269 | 0.934532066 | 0.350029503 | 0.794567558 |
| 1.282775745 | -0.934372828 | 0.350111609 | 0.79467375 |
| 1.182651539 | 0.934365526 | 0.350115374 | 0.79467375 |
| 0.610652542 | -0.934193014 | 0.350204339 | 0.794809862 |
| 0.225793853 | 0.934151581 | 0.350225708 | 0.794809862 |
| 0.912123088 | 0.934135526 | 0.350233988 | 0.794809862 |
| 0.4829572 | -0.934078879 | 0.350263206 | 0.794831804 |
| 0.748672531 | -0.933974712 | 0.350316937 | 0.794909367 |
| 3.235798272 | 0.933926833 | 0.350341636 | 0.794921047 |
| 2.012246445 | 0.933870971 | 0.350370455 | 0.794942073 |
| 1.151735444 | 0.933678197 | 0.350469915 | 0.795071092 |
| 0.290910191 | 0.933666961 | 0.350475713 | 0.795071092 |
| 1.970943168 | -0.933647053 | 0.350485985 | 0.795071092 |
| 0.689250878 | -0.933578346 | 0.35052144 | 0.79507962 |
| 0.470724191 | 0.933563976 | 0.350528855 | 0.79507962 |
| 0.72235051 | 0.933425003 | 0.350600576 | 0.795197937 |
| 0.261947879 | -0.933212508 | 0.350710258 | 0.795402336 |
| 2.021152474 | 0.933137705 | 0.350748874 | 0.795445544 |
| 2.597827692 | -0.933080404 | 0.350778456 | 0.795468262 |
| 2.582968052 | -0.932895203 | 0.350874079 | 0.795558482 |
| 0.222248124 | -0.932891735 | 0.35087587 | 0.795558482 |
| 1.534917916 | 0.93288966 | 0.350876942 | 0.795558482 |
| 0.666910752 | 0.932731225 | 0.350958758 | 0.795655511 |
| 0.656176424 | 0.932731 | 0.350958875 | 0.795655511 |
| 1.105516477 | -0.932642554 | 0.351004554 | 0.795714702 |
| 0.294824286 | -0.932418067 | 0.351120512 | 0.795933193 |
| 0.512832823 | 0.932364118 | 0.351148382 | 0.795951994 |
| 0.454504156 | -0.932220161 | 0.351222758 | 0.796032493 |
| 1.106410202 | 0.932198838 | 0.351233776 | 0.796032493 |
| 0.641774121 | 0.932150228 | 0.351258893 | 0.796032493 |
| 1.499798537 | -0.93214343 | 0.351262406 | 0.796032493 |
| 0.087304154 | 0.932072916 | 0.351298844 | 0.796032493 |
| 0.115992397 | -0.932068032 | 0.351301368 | 0.796032493 |
| 2.562061517 | -0.932014414 | 0.351329076 | 0.796050913 |
| 0.32387846 | -0.931829438 | 0.351424679 | 0.796214406 |
| 0.099301259 | 0.931799025 | 0.351440399 | 0.796214406 |
| 0.24559926 | -0.931645272 | 0.351519879 | 0.796350099 |
| 0.137538696 | -0.931519449 | 0.351584929 | 0.796396145 |
| 0.260526198 | 0.931497566 | 0.351596243 | 0.796396145 |
| 1.078043578 | -0.931492297 | 0.351598967 | 0.796396145 |
| 0.667880338 | -0.931449558 | 0.351621066 | 0.796401833 |
| 1.550241161 | -0.931363952 | 0.351665331 | 0.796457722 |
| 0.139342446 | -0.931256539 | 0.351720878 | 0.796539155 |

| | | | |
|---|---|---|---|
| 0.276207122 | 0.931129027 | 0.351786825 | 0.796644132 |
| 0.190657928 | 0.931039996 | 0.351832875 | 0.79670404 |
| 1.189057899 | 0.930969232 | 0.35186948 | 0.796742556 |
| 1.042547953 | 0.930788789 | 0.35196283 | 0.796905703 |
| 0.26757047 | 0.930660528 | 0.352029194 | 0.796905703 |
| 1.500271321 | 0.930609286 | 0.352055709 | 0.796905703 |
| 0.294598331 | -0.930601486 | 0.352059746 | 0.796905703 |
| 0.910744711 | 0.930597583 | 0.352061765 | 0.796905703 |
| 1.103048134 | 0.930578679 | 0.352071547 | 0.796905703 |
| 0.210232209 | 0.930548617 | 0.352087104 | 0.796905703 |
| 0.522572211 | 0.930479759 | 0.352122739 | 0.796905703 |
| 0.536182017 | -0.930450999 | 0.352137624 | 0.796905703 |
| 0.124173903 | 0.930422192 | 0.352152533 | 0.796905703 |
| 0.243395861 | -0.9303862 | 0.352171161 | 0.796905703 |
| 3.249572185 | -0.930375432 | 0.352176735 | 0.796905703 |
| 0.75474644 | 0.930204041 | 0.35226545 | 0.797062088 |
| 0.28623026 | -0.930095465 | 0.352321658 | 0.797097996 |
| 0.375734934 | 0.929991383 | 0.352375546 | 0.797097996 |
| 0.45554194 | -0.929968303 | 0.352387496 | 0.797097996 |
| 0.341717783 | -0.929956925 | 0.352393388 | 0.797097996 |
| 0.207214129 | -0.929919115 | 0.352412965 | 0.797097996 |
| 0.144705876 | 0.929907851 | 0.352418798 | 0.797097996 |
| 1.225503727 | -0.929884071 | 0.352431111 | 0.797097996 |
| 0.950712292 | -0.929859931 | 0.352443612 | 0.797097996 |
| 0.110850741 | -0.929831744 | 0.352458208 | 0.797097996 |
| 0.073475343 | -0.929794743 | 0.352477369 | 0.797097996 |
| 0.337231248 | -0.929735579 | 0.352508008 | 0.797122948 |
| 0.100234705 | -0.929631988 | 0.352561659 | 0.79719993 |
| 0.311906531 | -0.92953541 | 0.352611683 | 0.797237286 |
| 0.508845991 | 0.92952438 | 0.352617397 | 0.797237286 |
| 0.138201245 | -0.929474541 | 0.352643213 | 0.797251322 |
| 0.488072012 | -0.929418511 | 0.352672238 | 0.797272609 |
| 0.200595581 | -0.929319259 | 0.352723657 | 0.797344515 |
| 2.565755248 | -0.929200754 | 0.352785057 | 0.797410266 |
| 1.088869704 | 0.929176139 | 0.352797811 | 0.797410266 |
| 2.013705414 | -0.929139739 | 0.352816673 | 0.797410266 |
| 1.07530876 | -0.929111715 | 0.352831194 | 0.797410266 |
| 2.026403934 | 0.929063627 | 0.352856113 | 0.797422258 |
| 0.370775988 | 0.928980783 | 0.352899046 | 0.797474955 |
| 0.109867911 | -0.928847495 | 0.352968127 | 0.797586733 |
| 0.202598344 | -0.928805236 | 0.352990031 | 0.797591901 |
| 0.336599161 | 0.928742791 | 0.353022399 | 0.797620711 |
| 1.250274571 | -0.928603605 | 0.353094553 | 0.797673697 |
| 0.444924535 | 0.928585799 | 0.353103784 | 0.797673697 |
| 0.325700106 | 0.928584018 | 0.353104708 | 0.797673697 |

| | | | |
|---|---|---|---|
| 0.79266798 | -0.928475938 | 0.353160743 | 0.797734494 |
| 2.075915279 | -0.928456424 | 0.353170861 | 0.797734494 |
| 2.550756752 | -0.928321964 | 0.353240584 | 0.797847656 |
| 0.472784297 | -0.928196958 | 0.353305412 | 0.797949753 |
| 2.023259803 | 0.92812659 | 0.353341908 | 0.797987852 |
| 0.251319202 | 0.928083834 | 0.353364085 | 0.79799361 |
| 0.151819575 | -0.927934742 | 0.353441422 | 0.798123928 |
| 0.779281631 | -0.927895629 | 0.353461712 | 0.798125419 |
| 1.039055568 | -0.927837943 | 0.353491639 | 0.798148667 |
| 0.681204668 | 0.927764726 | 0.353529625 | 0.79819011 |
| 0.069665063 | 0.927662051 | 0.353582899 | 0.798266063 |
| 0.219696064 | 0.927559324 | 0.353636206 | 0.798342079 |
| 0.105773541 | -0.927473925 | 0.353680524 | 0.798379839 |
| 0.519718191 | -0.927451418 | 0.353692205 | 0.798379839 |
| 0.805699354 | -0.927270577 | 0.353786067 | 0.798547378 |
| 0.168910861 | 0.927150504 | 0.353848397 | 0.798643729 |
| 0.406905724 | -0.926966686 | 0.353943831 | 0.798662754 |
| 0.094120577 | -0.926964276 | 0.353945083 | 0.798662754 |
| 0.085460703 | -0.926931339 | 0.353962185 | 0.798662754 |
| 0.250461747 | -0.92692907 | 0.353963363 | 0.798662754 |
| 2.501230878 | -0.926924081 | 0.353965953 | 0.798662754 |
| 1.594984417 | -0.926865062 | 0.353996599 | 0.798662754 |
| 0.426983552 | -0.926836182 | 0.354011596 | 0.798662754 |
| 0.521060559 | 0.926831602 | 0.354013974 | 0.798662754 |
| 0.139645804 | 0.926711822 | 0.354076178 | 0.798725685 |
| 0.1848932 | -0.926663462 | 0.354101294 | 0.798725685 |
| 0.712072976 | -0.926653667 | 0.354106381 | 0.798725685 |
| 1.064375565 | 0.926619393 | 0.354124182 | 0.798725685 |
| 2.555830754 | 0.926555949 | 0.354157135 | 0.798725685 |
| 0.087170138 | 0.926550937 | 0.354159739 | 0.798725685 |
| 0.231231014 | 0.926513057 | 0.354179415 | 0.798725756 |
| 1.17059231 | 0.926414553 | 0.354230584 | 0.798796843 |
| 0.422129538 | 0.926129229 | 0.354378826 | 0.799046944 |
| 0.141703481 | -0.926125433 | 0.354380798 | 0.799046944 |
| 0.576793591 | -0.926006318 | 0.354442697 | 0.799142193 |
| 0.201609872 | 0.925865438 | 0.354515915 | 0.799262951 |
| 0.441822241 | 0.925729606 | 0.354586518 | 0.799377802 |
| 0.753017639 | 0.925490162 | 0.354710999 | 0.799614093 |
| 0.199425235 | 0.92527468 | 0.354823046 | 0.799742161 |
| 0.339040673 | 0.925274139 | 0.354823327 | 0.799742161 |
| 1.262650634 | 0.925238491 | 0.354841866 | 0.799742161 |
| 0.530432744 | 0.925229599 | 0.35484649 | 0.799742161 |
| 0.480906192 | 0.924938432 | 0.354997934 | 0.800029295 |
| 0.408446744 | -0.924908998 | 0.355013246 | 0.800029295 |
| 0.11176637 | -0.924831481 | 0.355053572 | 0.800075827 |

| | | | |
|---|---|---|---|
| 2.074417566 | -0.924697311 | 0.355123379 | 0.800188779 |
| 1.163413561 | -0.924638951 | 0.355153745 | 0.800212854 |
| 0.342817781 | -0.924533749 | 0.355208489 | 0.80029185 |
| 0.307800349 | 0.924437248 | 0.355258709 | 0.800360647 |
| 2.579122656 | -0.924278907 | 0.355341122 | 0.800496081 |
| 1.21767991 | 0.924190622 | 0.355387077 | 0.800496081 |
| 0.210952887 | -0.924145904 | 0.355410356 | 0.800496081 |
| 1.97416782 | -0.92413519 | 0.355415934 | 0.800496081 |
| 0.390866711 | 0.924116561 | 0.355425632 | 0.800496081 |
| 0.145416589 | 0.924094809 | 0.355436956 | 0.800496081 |
| 0.253490064 | -0.924024649 | 0.355473482 | 0.800534 |
| 2.004137218 | -0.923943389 | 0.355515791 | 0.800543075 |
| 0.611554817 | 0.923941276 | 0.355516891 | 0.800543075 |
| 0.556677421 | -0.923897267 | 0.355539806 | 0.800550337 |
| 0.443681985 | -0.923709838 | 0.355637409 | 0.800676632 |
| 0.252720843 | -0.923706897 | 0.35563894 | 0.800676632 |
| 0.580388216 | 0.923676108 | 0.355654975 | 0.800676632 |
| 0.659777498 | 0.923458657 | 0.355768236 | 0.800887267 |
| 2.013834741 | 0.923346954 | 0.355826426 | 0.800931294 |
| 0.160951546 | 0.923344687 | 0.355827607 | 0.800931294 |
| 0.126055342 | 0.923264636 | 0.355869313 | 0.800931294 |
| 0.299595857 | 0.923222528 | 0.355891251 | 0.800931294 |
| 0.479334428 | 0.923221289 | 0.355891897 | 0.800931294 |
| 2.018237167 | 0.923194243 | 0.355905989 | 0.800931294 |
| 1.20234731 | -0.923030798 | 0.355991156 | 0.800995121 |
| 1.139520683 | -0.92302668 | 0.355993301 | 0.800995121 |
| 0.585374955 | 0.923026388 | 0.355993454 | 0.800995121 |
| 0.845173827 | -0.922971096 | 0.356022268 | 0.801015626 |
| 0.358486874 | 0.922876173 | 0.356071739 | 0.801049115 |
| 1.566323038 | -0.922866929 | 0.356076557 | 0.801049115 |
| 1.655799891 | 0.922726955 | 0.356149515 | 0.801122698 |
| 1.030929338 | -0.922710357 | 0.356158167 | 0.801122698 |
| 0.848063105 | -0.922690769 | 0.356168378 | 0.801122698 |
| 0.133883758 | -0.922455244 | 0.356291165 | 0.801327026 |
| 2.537187624 | -0.922440914 | 0.356298637 | 0.801327026 |
| 2.047198117 | 0.922158743 | 0.35644578 | 0.801613613 |
| 0.299261445 | -0.92192535 | 0.356567515 | 0.801779032 |
| 0.630105644 | 0.921914623 | 0.356573111 | 0.801779032 |
| 1.16281714 | -0.921904302 | 0.356578495 | 0.801779032 |
| 1.083273824 | 0.921756199 | 0.356655759 | 0.801855068 |
| 0.451334765 | 0.921736191 | 0.356666198 | 0.801855068 |
| 3.233333608 | -0.921726073 | 0.356671477 | 0.801855068 |
| 0.098671184 | 0.921625651 | 0.356723874 | 0.801928523 |
| 0.709461429 | -0.921555479 | 0.35676049 | 0.801966496 |
| 3.255810346 | 0.921445342 | 0.356817965 | 0.801996133 |

| | | | |
|---|---|---|---|
| 0.178539344 | 0.921406555 | 0.356838208 | 0.801996133 |
| 2.044958266 | -0.92136643 | 0.356859149 | 0.801996133 |
| 0.771963244 | -0.921354142 | 0.356865563 | 0.801996133 |
| 0.167642224 | 0.92134123 | 0.356872301 | 0.801996133 |
| 1.221062022 | 0.921295623 | 0.356896106 | 0.801999368 |
| 1.300556062 | 0.921223009 | 0.356934008 | 0.801999368 |
| 0.283597746 | 0.921207639 | 0.356942031 | 0.801999368 |
| 0.216397559 | -0.921182791 | 0.356955001 | 0.801999368 |
| 0.248383268 | -0.921028875 | 0.357035352 | 0.801999368 |
| 2.018167123 | -0.920943131 | 0.357080119 | 0.801999368 |
| 1.041776551 | 0.920899266 | 0.357103022 | 0.801999368 |
| 1.041776551 | 0.920899266 | 0.357103022 | 0.801999368 |
| 1.591901129 | -0.920896524 | 0.357104453 | 0.801999368 |
| 1.591901129 | -0.920896524 | 0.357104453 | 0.801999368 |
| 1.591901129 | -0.920896524 | 0.357104453 | 0.801999368 |
| 1.089785461 | -0.920885046 | 0.357110447 | 0.801999368 |
| 0.3496231 | -0.920785953 | 0.35716219 | 0.802003721 |
| 0.215389009 | -0.920749219 | 0.357181373 | 0.802003721 |
| 2.571103726 | 0.920733323 | 0.357189674 | 0.802003721 |
| 0.140963487 | -0.920664144 | 0.357225802 | 0.802003721 |
| 0.726998716 | -0.920661001 | 0.357227443 | 0.802003721 |
| 0.185376604 | -0.92065456 | 0.357230807 | 0.802003721 |
| 0.220050297 | 0.920616921 | 0.357250465 | 0.802003721 |
| 0.472422432 | -0.920517602 | 0.357302339 | 0.802075889 |
| 1.641179971 | -0.920431734 | 0.357347192 | 0.802095759 |
| 0.433722948 | 0.92042512 | 0.357350646 | 0.802095759 |
| 0.112064778 | 0.920262982 | 0.357435349 | 0.80224159 |
| 0.219275492 | -0.920182955 | 0.35747716 | 0.802291145 |
| 0.470108792 | -0.920017187 | 0.357563778 | 0.802407495 |
| 0.150571781 | 0.919972238 | 0.357587267 | 0.802407495 |
| 0.360276561 | -0.919947631 | 0.357600126 | 0.802407495 |
| 0.317999726 | -0.919887592 | 0.357631504 | 0.802407495 |
| 0.403127017 | 0.919841142 | 0.35765578 | 0.802407495 |
| 0.600727171 | 0.919830422 | 0.357661383 | 0.802407495 |
| 1.048175216 | 0.919781626 | 0.357686887 | 0.802407495 |
| 1.048175216 | 0.919781626 | 0.357686887 | 0.802407495 |
| 0.607579624 | -0.919729821 | 0.357713965 | 0.802423967 |
| 3.254821729 | -0.919659994 | 0.357750465 | 0.802461569 |
| 1.074500068 | -0.919510463 | 0.357828635 | 0.802592633 |
| 0.257621912 | -0.919417463 | 0.357877259 | 0.802657413 |
| 0.639896304 | -0.919376484 | 0.357898685 | 0.802661192 |
| 0.296909464 | 0.919322511 | 0.357926907 | 0.802671153 |
| 0.512124863 | -0.91926678 | 0.357956049 | 0.802671153 |
| 3.247690767 | -0.919254725 | 0.357962353 | 0.802671153 |
| 0.068480849 | 0.919191773 | 0.357995274 | 0.802700703 |

| | | | |
|---|---|---|---|
| 0.310907119 | -0.919043447 | 0.358072847 | 0.802776428 |
| 0.143107969 | 0.919023683 | 0.358083185 | 0.802776428 |
| 0.0758469 | 0.918976594 | 0.358107815 | 0.802776428 |
| 2.524830441 | 0.918899404 | 0.358148191 | 0.802776428 |
| 0.553202812 | -0.91887912 | 0.358158802 | 0.802776428 |
| 1.054310958 | -0.918877614 | 0.35815959 | 0.802776428 |
| 1.436851378 | -0.918862955 | 0.358167259 | 0.802776428 |
| 0.275968444 | -0.918719683 | 0.358242212 | 0.802801094 |
| 1.965160322 | 0.918591842 | 0.358309101 | 0.802801094 |
| 0.290401833 | 0.918579905 | 0.358315347 | 0.802801094 |
| 0.203774607 | 0.918550743 | 0.358330606 | 0.802801094 |
| 0.158656784 | -0.918502662 | 0.358355766 | 0.802801094 |
| 0.509765076 | 0.918354228 | 0.358433446 | 0.802801094 |
| 0.426916066 | 0.918344218 | 0.358438684 | 0.802801094 |
| 0.264422988 | -0.918332552 | 0.35844479 | 0.802801094 |
| 2.503040002 | 0.918287847 | 0.358468188 | 0.802801094 |
| 1.026293248 | 0.918207365 | 0.358510314 | 0.802801094 |
| 1.026293248 | 0.918207365 | 0.358510314 | 0.802801094 |
| 1.026293248 | 0.918207365 | 0.358510314 | 0.802801094 |
| 1.026293248 | 0.918207365 | 0.358510314 | 0.802801094 |
| 0.301339235 | -0.918176662 | 0.358526385 | 0.802801094 |
| 3.236453018 | 0.918172179 | 0.358528732 | 0.802801094 |
| 3.236453018 | 0.918172179 | 0.358528732 | 0.802801094 |
| 0.101644586 | -0.918172139 | 0.358528752 | 0.802801094 |
| 2.561002688 | 0.91816273 | 0.358533678 | 0.802801094 |
| 0.97799664 | 0.918019698 | 0.358608553 | 0.802867969 |
| 0.094613805 | 0.917992833 | 0.358622618 | 0.802867969 |
| 0.323054506 | -0.917992515 | 0.358622785 | 0.802867969 |
| 0.233699155 | 0.91789125 | 0.358675803 | 0.802938609 |
| 0.995881878 | 0.91782883 | 0.358708486 | 0.802938609 |
| 0.561164886 | 0.917819095 | 0.358713584 | 0.802938609 |
| 0.482720239 | -0.917732816 | 0.358758763 | 0.802995529 |
| 0.368910716 | 0.917575106 | 0.358841356 | 0.803042574 |
| 0.194339943 | -0.917547883 | 0.358855614 | 0.803042574 |
| 0.194672055 | -0.91754356 | 0.358857878 | 0.803042574 |
| 0.736304092 | 0.917525533 | 0.358867319 | 0.803042574 |
| 0.130315829 | 0.917504116 | 0.358878537 | 0.803042574 |
| 1.537542214 | 0.917415606 | 0.358924898 | 0.803102113 |
| 0.967835989 | -0.917331134 | 0.358969148 | 0.803135875 |
| 1.434185448 | -0.917220042 | 0.359027346 | 0.803135875 |
| 0.290973052 | -0.917211011 | 0.359032078 | 0.803135875 |
| 2.527586334 | -0.917206334 | 0.359034529 | 0.803135875 |
| 1.105985534 | -0.917198225 | 0.359038777 | 0.803135875 |
| 0.62988997 | -0.917129509 | 0.359074779 | 0.803135875 |
| 2.090776889 | -0.917085166 | 0.359098013 | 0.803135875 |

| | | | |
|---|---|---|---|
| 0.273878745 | 0.917066638 | 0.359107722 | 0.803135875 |
| 0.289389849 | 0.917026783 | 0.359128606 | 0.803135875 |
| 0.125724393 | 0.916984982 | 0.35915051 | 0.803135875 |
| 0.440631074 | -0.916972073 | 0.359157275 | 0.803135875 |
| 1.029308374 | 0.916760589 | 0.359268109 | 0.803312661 |
| 0.169873065 | 0.916745823 | 0.359275848 | 0.803312661 |
| 1.109805281 | -0.916533214 | 0.359387295 | 0.803473525 |
| 0.682733773 | -0.916472155 | 0.359419305 | 0.803473525 |
| 0.082773348 | -0.916447848 | 0.359432049 | 0.803473525 |
| 2.510749403 | -0.916355339 | 0.359480552 | 0.803473525 |
| 0.172959411 | -0.916353149 | 0.3594817 | 0.803473525 |
| 0.718328402 | -0.916338856 | 0.359489194 | 0.803473525 |
| 0.656509195 | 0.916290296 | 0.359514656 | 0.803473525 |
| 0.196148209 | -0.916241221 | 0.35954039 | 0.803473525 |
| 0.332818839 | -0.916236717 | 0.359542751 | 0.803473525 |
| 0.390794571 | -0.916194544 | 0.359564867 | 0.803473525 |
| 1.039804527 | -0.916143554 | 0.359591607 | 0.803473525 |
| 0.175100791 | 0.916121888 | 0.359602969 | 0.803473525 |
| 0.569487647 | 0.916099537 | 0.359614691 | 0.803473525 |
| 0.360990034 | -0.916080913 | 0.359624458 | 0.803473525 |
| 0.132571953 | -0.915968785 | 0.359683267 | 0.803560761 |
| 0.088117261 | 0.915846932 | 0.359747184 | 0.803659396 |
| 0.332121848 | -0.915754532 | 0.359795656 | 0.803662739 |
| 0.348923692 | -0.915742025 | 0.359802218 | 0.803662739 |
| 0.671909073 | 0.915711378 | 0.359818296 | 0.803662739 |
| 0.333708481 | 0.915693365 | 0.359827746 | 0.803662739 |
| 1.582908051 | -0.915484911 | 0.35993712 | 0.803794295 |
| 0.317765131 | 0.915466111 | 0.359946985 | 0.803794295 |
| 0.556418238 | -0.915462147 | 0.359949065 | 0.803794295 |
| 1.098883092 | 0.915430397 | 0.359965727 | 0.803794295 |
| 0.176946261 | -0.915354996 | 0.360005296 | 0.80381374 |
| 0.181083308 | -0.915338459 | 0.360013975 | 0.80381374 |
| 0.799947048 | -0.915210689 | 0.360081034 | 0.803881689 |
| 2.653690821 | -0.91520513 | 0.360083952 | 0.803881689 |
| 0.312234257 | -0.915153544 | 0.360111029 | 0.803897996 |
| 1.084764791 | -0.91506716 | 0.360156374 | 0.803955082 |
| 1.120306618 | 0.914898153 | 0.3602451 | 0.804049377 |
| 0.527861886 | 0.91485691 | 0.360266754 | 0.804049377 |
| 0.130423918 | -0.914830582 | 0.360280578 | 0.804049377 |
| 1.226759934 | 0.914830228 | 0.360280763 | 0.804049377 |
| 0.706030757 | 0.914798359 | 0.360297496 | 0.804049377 |
| 0.174671438 | -0.914739954 | 0.360328164 | 0.804065889 |
| 0.338506894 | -0.914708943 | 0.360344448 | 0.804065889 |
| 2.497439993 | 0.914619359 | 0.360391492 | 0.804123738 |
| 0.080816694 | 0.914571638 | 0.360416554 | 0.804123738 |

| | | | |
|---|---|---|---|
| 1.36887125 | 0.914531976 | 0.360437384 | 0.804123738 |
| 0.863874351 | -0.914493553 | 0.360457564 | 0.804123738 |
| 0.393704997 | 0.914421043 | 0.360495649 | 0.804123738 |
| 1.135922377 | 0.914390078 | 0.360511913 | 0.804123738 |
| 0.163830131 | -0.914382197 | 0.360516053 | 0.804123738 |
| 0.319077251 | -0.914354449 | 0.360530629 | 0.804123738 |
| 0.4973379 | 0.914298117 | 0.36056022 | 0.804123738 |
| 2.02321585 | -0.914274461 | 0.360572647 | 0.804123738 |
| 1.080783825 | 0.914213292 | 0.360604781 | 0.804123738 |
| 0.164487416 | -0.914207725 | 0.360607706 | 0.804123738 |
| 3.241367887 | -0.914123714 | 0.360651843 | 0.804178054 |
| 0.628302926 | 0.914069136 | 0.360680519 | 0.80419789 |
| 0.430051984 | 0.913962446 | 0.360736579 | 0.804241609 |
| 0.399893816 | -0.91395653 | 0.360739688 | 0.804241609 |
| 0.362817572 | -0.913912352 | 0.360762903 | 0.804249265 |
| 0.610346015 | -0.913796279 | 0.360823902 | 0.804326739 |
| 0.339570747 | 0.913739847 | 0.360853561 | 0.804326739 |
| 0.356894981 | -0.913721684 | 0.360863107 | 0.804326739 |
| 0.184946232 | 0.913695658 | 0.360876786 | 0.804326739 |
| 1.568979331 | -0.913528569 | 0.360964615 | 0.804478393 |
| 1.485765341 | -0.913365947 | 0.361050109 | 0.804560865 |
| 1.456921756 | 0.913363495 | 0.361051398 | 0.804560865 |
| 0.119075808 | -0.913345261 | 0.361060985 | 0.804560865 |
| 0.188029842 | -0.913193264 | 0.361140906 | 0.804676538 |
| 1.09514027 | 0.913171257 | 0.361152478 | 0.804676538 |
| 0.165611544 | 0.913068389 | 0.361206575 | 0.804687343 |
| 0.277229341 | -0.912990216 | 0.361247687 | 0.804687343 |
| 0.217171085 | 0.912986526 | 0.361249628 | 0.804687343 |
| 0.229830655 | 0.91292935 | 0.3612797 | 0.804687343 |
| 1.975245809 | -0.912925209 | 0.361281878 | 0.804687343 |
| 0.211850806 | -0.912911827 | 0.361288917 | 0.804687343 |
| 0.359825851 | -0.912897869 | 0.361296259 | 0.804687343 |
| 1.519176333 | -0.912860982 | 0.361315661 | 0.804687343 |
| 2.02454303 | -0.912765928 | 0.361365662 | 0.804722834 |
| 0.352715792 | -0.912755435 | 0.361371182 | 0.804722834 |
| 0.163139542 | -0.912573547 | 0.361466872 | 0.804891839 |
| 3.234862067 | -0.912418304 | 0.361548558 | 0.805029642 |
| 0.585538598 | -0.912305285 | 0.361608033 | 0.805117978 |
| 0.4358875 | -0.912249043 | 0.361637632 | 0.80513209 |
| 1.005191621 | -0.912217989 | 0.361653976 | 0.80513209 |
| 0.262590627 | 0.912138922 | 0.361695591 | 0.805180648 |
| 0.260759922 | -0.912010884 | 0.361762988 | 0.80528659 |
| 3.258134767 | -0.911874344 | 0.361834869 | 0.80540174 |
| 0.332515681 | 0.911739452 | 0.36190589 | 0.80540174 |
| 1.699804466 | -0.911737312 | 0.361907017 | 0.80540174 |

| | | | |
| --- | --- | --- | --- |
| 0.199459816 | -0.911671662 | 0.361941586 | 0.80540174 |
| 0.41463101 | 0.911624658 | 0.361966337 | 0.80540174 |
| 0.203290542 | 0.911613458 | 0.361972236 | 0.80540174 |
| 0.294136572 | 0.911607558 | 0.361975342 | 0.80540174 |
| 3.244015047 | -0.911584917 | 0.361987266 | 0.80540174 |
| 0.081526465 | 0.911537331 | 0.362012326 | 0.80540174 |
| 0.284987477 | -0.911518102 | 0.362022452 | 0.80540174 |
| 0.218493002 | -0.911498798 | 0.362032619 | 0.80540174 |
| 2.620315059 | -0.911234862 | 0.362171639 | 0.805620266 |
| 0.987703189 | 0.911176319 | 0.362202479 | 0.805620266 |
| 2.811863161 | 0.911143597 | 0.362219718 | 0.805620266 |
| 2.565565093 | -0.91110047 | 0.362242439 | 0.805620266 |
| 0.145370275 | 0.911027658 | 0.362280801 | 0.805620266 |
| 0.239367538 | 0.91101397 | 0.362288013 | 0.805620266 |
| 0.460815412 | 0.910997305 | 0.362296794 | 0.805620266 |
| 0.214183917 | 0.910993264 | 0.362298923 | 0.805620266 |
| 0.439914328 | -0.910973801 | 0.362309178 | 0.805620266 |
| 2.533587704 | 0.910835285 | 0.362382168 | 0.805738499 |
| 0.324736945 | 0.910792257 | 0.362404843 | 0.805744852 |
| 0.265714406 | -0.910751412 | 0.362426369 | 0.805748649 |
| 0.25255988 | -0.910679904 | 0.362464056 | 0.805788374 |
| 0.174257926 | 0.910616924 | 0.36249725 | 0.805818108 |
| 0.201813372 | -0.91050707 | 0.362555155 | 0.805893578 |
| 1.050800848 | 0.91047731 | 0.362570843 | 0.805893578 |
| 0.645403956 | 0.910309795 | 0.362659155 | 0.805981737 |
| 0.227396774 | -0.910287325 | 0.362671001 | 0.805981737 |
| 0.081943603 | -0.910233614 | 0.362699321 | 0.805981737 |
| 0.280881854 | -0.910200454 | 0.362716805 | 0.805981737 |
| 0.342297209 | -0.91019777 | 0.36271822 | 0.805981737 |
| 0.15924906 | -0.910158099 | 0.362739138 | 0.805981737 |
| 0.278584731 | -0.910138885 | 0.36274927 | 0.805981737 |
| 0.154437185 | -0.909987255 | 0.362829231 | 0.806063192 |
| 0.152875511 | -0.909976055 | 0.362835138 | 0.806063192 |
| 0.319310107 | -0.909910096 | 0.362869925 | 0.806063192 |
| 0.170437366 | 0.909839358 | 0.362907235 | 0.806063192 |
| 0.170437366 | 0.909839358 | 0.362907235 | 0.806063192 |
| 0.625363943 | -0.909794148 | 0.362931082 | 0.806063192 |
| 0.187695903 | -0.909771737 | 0.362942903 | 0.806063192 |
| 3.245237868 | -0.909720423 | 0.362969971 | 0.806063192 |
| 0.074988861 | 0.909701517 | 0.362979944 | 0.806063192 |
| 0.328245953 | -0.909693478 | 0.362984185 | 0.806063192 |
| 1.312240129 | 0.909607295 | 0.36302965 | 0.806070331 |
| 0.217853975 | 0.909575803 | 0.363046265 | 0.806070331 |
| 0.609324023 | -0.909568123 | 0.363050316 | 0.806070331 |
| 0.544901359 | -0.90952878 | 0.363071073 | 0.806070331 |

| | | | |
|---|---|---|---|
| 0.118686893 | 0.909499488 | 0.363086528 | 0.806070331 |
| 0.111483406 | -0.909386815 | 0.363145979 | 0.806131143 |
| 0.281418321 | -0.909372422 | 0.363153574 | 0.806131143 |
| 0.672180285 | -0.909188255 | 0.363250763 | 0.806271585 |
| 0.831838652 | 0.909177379 | 0.363256503 | 0.806271585 |
| 0.527160189 | -0.909104567 | 0.363294932 | 0.806297711 |
| 2.014974463 | -0.90907993 | 0.363307936 | 0.806297711 |
| 0.303616931 | 0.908966386 | 0.363367869 | 0.806386706 |
| 0.721430201 | -0.908815359 | 0.363447598 | 0.806473259 |
| 2.517849596 | -0.908744635 | 0.363484938 | 0.806473259 |
| 0.260075279 | -0.908737628 | 0.363488637 | 0.806473259 |
| 0.158493647 | 0.908713401 | 0.363501429 | 0.806473259 |
| 0.488267722 | -0.908704649 | 0.363506049 | 0.806473259 |
| 1.131705754 | 0.908519772 | 0.363603672 | 0.806572187 |
| 1.021335221 | -0.908485203 | 0.363621928 | 0.806572187 |
| 1.621803809 | -0.90845923 | 0.363635645 | 0.806572187 |
| 1.483636147 | -0.908454877 | 0.363637943 | 0.806572187 |
| 0.097490836 | 0.908432371 | 0.363649829 | 0.806572187 |
| 0.720960472 | -0.908392857 | 0.363670698 | 0.806574474 |
| 0.255659674 | -0.908209859 | 0.363767356 | 0.806653859 |
| 3.228268614 | 0.908197951 | 0.363773647 | 0.806653859 |
| 0.616430945 | -0.908156292 | 0.363795653 | 0.806653859 |
| 0.531007313 | -0.908114042 | 0.363817972 | 0.806653859 |
| 3.241313012 | 0.908064987 | 0.363843888 | 0.806653859 |
| 3.241313012 | 0.908064987 | 0.363843888 | 0.806653859 |
| 0.28754416 | 0.908032272 | 0.363861172 | 0.806653859 |
| 0.294888172 | -0.908024625 | 0.363865211 | 0.806653859 |
| 0.223689439 | -0.90796844 | 0.363894896 | 0.806675682 |
| 1.119549907 | 0.907918657 | 0.363921199 | 0.806682701 |
| 1.654390183 | 0.907883884 | 0.363939573 | 0.806682701 |
| 0.277070674 | -0.907803505 | 0.363982046 | 0.806682701 |
| 0.4761166 | -0.907775931 | 0.363996618 | 0.806682701 |
| 1.667850226 | 0.907767263 | 0.364001198 | 0.806682701 |
| 0.645320842 | -0.907737159 | 0.364017106 | 0.806682701 |
| 0.107012844 | -0.907669989 | 0.364052604 | 0.806708501 |
| 0.086770252 | -0.907640042 | 0.364068432 | 0.806708501 |
| 0.583130892 | -0.90750663 | 0.364138945 | 0.806820775 |
| 0.473245067 | 0.907415377 | 0.364187181 | 0.806855038 |
| 1.614111793 | 0.907398646 | 0.364196025 | 0.806855038 |
| 0.174391745 | -0.90736475 | 0.364213944 | 0.806855038 |
| 0.08890976 | 0.907198557 | 0.364301807 | 0.806986566 |
| 0.470472286 | -0.907091554 | 0.364358384 | 0.806986566 |
| 0.349528059 | 0.907043176 | 0.364383966 | 0.806986566 |
| 0.33068246 | 0.907038764 | 0.364386299 | 0.806986566 |
| 1.128275313 | 0.907011613 | 0.364400656 | 0.806986566 |

| | | | |
|---|---|---|---|
| 0.774454543 | -0.906938975 | 0.364439069 | 0.806986566 |
| 0.4442677 | -0.906912648 | 0.364452992 | 0.806986566 |
| 0.48101638 | 0.906851009 | 0.364485591 | 0.806986566 |
| 0.104718724 | -0.90683405 | 0.364494561 | 0.806986566 |
| 0.284939303 | -0.906793192 | 0.364516171 | 0.806986566 |
| 0.128327316 | -0.906792986 | 0.36451628 | 0.806986566 |
| 0.237318385 | -0.90676735 | 0.364529839 | 0.806986566 |
| 2.599666783 | -0.90676451 | 0.364531341 | 0.806986566 |
| 1.517493304 | 0.906676777 | 0.364577748 | 0.807045357 |
| 0.370875181 | 0.906559453 | 0.364639812 | 0.8071388 |
| 3.232704295 | -0.906519435 | 0.364660983 | 0.807141719 |
| 0.49661011 | 0.906418768 | 0.364714243 | 0.807152013 |
| 0.977994949 | -0.906409825 | 0.364718974 | 0.807152013 |
| 0.187224437 | -0.906372305 | 0.364738826 | 0.807152013 |
| 0.115214151 | 0.906360557 | 0.364745043 | 0.807152013 |
| 1.08137979 | -0.906196009 | 0.364832115 | 0.807300758 |
| 0.087699932 | -0.906130532 | 0.364866767 | 0.807333497 |
| 0.411269445 | 0.90604133 | 0.364913977 | 0.807394019 |
| 0.281739122 | 0.905843593 | 0.365018644 | 0.807533705 |
| 0.315992823 | 0.905823568 | 0.365029245 | 0.807533705 |
| 0.131613618 | 0.905809493 | 0.365036695 | 0.807533705 |
| 0.408218625 | -0.905710172 | 0.365089277 | 0.807606085 |
| 1.270834818 | 0.905590285 | 0.365152753 | 0.807671737 |
| 2.520922098 | 0.905557959 | 0.365169869 | 0.807671737 |
| 1.555862745 | 0.90544359 | 0.365230431 | 0.807671737 |
| 0.282941108 | 0.90543116 | 0.365237014 | 0.807671737 |
| 0.218195002 | -0.905387899 | 0.365259924 | 0.807671737 |
| 0.275704782 | -0.905346163 | 0.365282028 | 0.807671737 |
| 0.497748811 | 0.90524214 | 0.365337121 | 0.807671737 |
| 0.310547096 | -0.90524148 | 0.365337471 | 0.807671737 |
| 0.310547096 | -0.90524148 | 0.365337471 | 0.807671737 |
| 0.310547096 | -0.90524148 | 0.365337471 | 0.807671737 |
| 0.310547096 | -0.90524148 | 0.365337471 | 0.807671737 |
| 1.602317059 | -0.905154516 | 0.365383534 | 0.807695427 |
| 0.13889262 | 0.905146239 | 0.365387918 | 0.807695427 |
| 3.243750014 | 0.904868977 | 0.365534804 | 0.807926186 |
| 2.528965355 | 0.904866964 | 0.36553587 | 0.807926186 |
| 0.253525415 | 0.904836666 | 0.365551924 | 0.807926186 |
| 0.210601629 | 0.904731567 | 0.365607614 | 0.808005346 |
| 2.610722912 | -0.904423549 | 0.365770856 | 0.808278041 |
| 0.230923108 | -0.904406153 | 0.365780077 | 0.808278041 |
| 2.066636506 | -0.904386219 | 0.365790643 | 0.808278041 |
| 0.088840671 | 0.904322655 | 0.365824337 | 0.808308565 |
| 0.139192248 | 0.904219832 | 0.365878846 | 0.808385074 |
| 0.152427718 | 0.904126654 | 0.365928247 | 0.808450288 |

| | | | |
| --- | --- | --- | --- |
| 0.160405266 | 0.90402717 | 0.365980994 | 0.808513023 |
| 0.462486725 | 0.903971063 | 0.366010746 | 0.808513023 |
| 0.10945144 | -0.903925186 | 0.366035073 | 0.808513023 |
| 2.523197051 | -0.903859307 | 0.366070009 | 0.808513023 |
| 0.177326773 | -0.903765717 | 0.366119644 | 0.808513023 |
| 0.102585187 | -0.903756381 | 0.366124596 | 0.808513023 |
| 3.235605188 | 0.903692339 | 0.366158563 | 0.808513023 |
| 2.512604621 | 0.903680344 | 0.366164925 | 0.808513023 |
| 0.278366873 | -0.903664383 | 0.366173391 | 0.808513023 |
| 0.428656448 | -0.903659235 | 0.366176121 | 0.808513023 |
| 0.590389972 | 0.903627584 | 0.36619291 | 0.808513023 |
| 0.297652818 | 0.90361788 | 0.366198057 | 0.808513023 |
| 0.526183024 | -0.903559332 | 0.366229114 | 0.808513023 |
| 1.059634688 | 0.903543762 | 0.366237373 | 0.808513023 |
| 0.70721278 | -0.903477897 | 0.366272314 | 0.808513023 |
| 2.016655782 | -0.90343796 | 0.366293501 | 0.808513023 |
| 0.548515446 | -0.903413734 | 0.366306354 | 0.808513023 |
| 0.296877246 | 0.903398219 | 0.366314585 | 0.808513023 |
| 1.133875541 | -0.903234446 | 0.36640148 | 0.808660915 |
| 1.566526711 | 0.903154631 | 0.366443833 | 0.808678026 |
| 1.031328493 | 0.90314487 | 0.366449013 | 0.808678026 |
| 0.226757201 | 0.903082903 | 0.366481897 | 0.808702642 |
| 2.578878094 | 0.902997964 | 0.366526976 | 0.808702642 |
| 0.297866187 | 0.902997559 | 0.36652719 | 0.808702642 |
| 1.159614225 | -0.902959788 | 0.366547237 | 0.808702642 |
| 0.693847688 | 0.902927316 | 0.366564472 | 0.808702642 |
| 0.293177162 | -0.902898985 | 0.36657951 | 0.808702642 |
| 0.153028981 | 0.90279141 | 0.366636611 | 0.808784729 |
| 0.23147513 | 0.902455322 | 0.366815045 | 0.809074432 |
| 2.549138208 | -0.902285478 | 0.366905238 | 0.809074432 |
| 0.352095619 | -0.902262529 | 0.366917425 | 0.809074432 |
| 0.229800742 | -0.902236523 | 0.366931237 | 0.809074432 |
| 0.442711688 | 0.902226061 | 0.366936793 | 0.809074432 |
| 0.230052975 | -0.902196389 | 0.366952553 | 0.809074432 |
| 2.614396779 | -0.902182155 | 0.366960112 | 0.809074432 |
| 0.124280687 | -0.902179031 | 0.366961772 | 0.809074432 |
| 0.121843638 | 0.90216965 | 0.366966754 | 0.809074432 |
| 0.643646986 | -0.902169312 | 0.366966934 | 0.809074432 |
| 0.223314342 | -0.902097489 | 0.367005083 | 0.809114665 |
| 0.486206527 | -0.902042398 | 0.367034346 | 0.809117952 |
| 0.709013771 | -0.902019753 | 0.367046375 | 0.809117952 |
| 1.039035505 | -0.901919087 | 0.367099851 | 0.809191963 |
| 0.376269545 | 0.901820319 | 0.367152324 | 0.809256691 |
| 0.143792694 | -0.901788887 | 0.367169024 | 0.809256691 |
| 0.481075944 | 0.9016269 | 0.367255096 | 0.809352601 |

| | | | |
|---|---|---|---|
| 1.159570156 | -0.90160029 | 0.367269237 | 0.809352601 |
| 2.028761651 | 0.901594604 | 0.367272259 | 0.809352601 |
| 0.452624953 | -0.901555492 | 0.367293043 | 0.809354537 |
| 0.362899718 | -0.901443117 | 0.367352765 | 0.809429299 |
| 0.393940191 | -0.901382704 | 0.367384874 | 0.809429299 |
| 1.552081994 | 0.901341868 | 0.367406579 | 0.809429299 |
| 0.18957683 | -0.901324899 | 0.367415599 | 0.809429299 |
| 0.242757879 | -0.901304157 | 0.367426624 | 0.809429299 |
| 0.300087755 | -0.901266915 | 0.367446421 | 0.809429299 |
| 0.526084122 | 0.901074426 | 0.36754875 | 0.809498005 |
| 0.691002017 | -0.901048021 | 0.367562788 | 0.809498005 |
| 0.19701056 | 0.901042481 | 0.367565733 | 0.809498005 |
| 0.18755319 | -0.90101758 | 0.367578973 | 0.809498005 |
| 1.112155387 | -0.900999215 | 0.367588737 | 0.809498005 |
| 0.522419123 | -0.900983542 | 0.36759707 | 0.809498005 |
| 2.096147869 | -0.900881609 | 0.36765127 | 0.809544908 |
| 0.963037083 | -0.900868595 | 0.367658191 | 0.809544908 |
| 0.564385279 | -0.900797221 | 0.367696146 | 0.809584636 |
| 0.201757951 | -0.900699183 | 0.367748283 | 0.809655585 |
| 0.537889883 | -0.900614172 | 0.367793497 | 0.809711284 |
| 2.029818566 | 0.900553786 | 0.367825615 | 0.809738149 |
| 0.332428484 | -0.900433539 | 0.367889579 | 0.809759811 |
| 0.163315671 | -0.900389116 | 0.367913211 | 0.809759811 |
| 0.801620998 | 0.900381384 | 0.367917324 | 0.809759811 |
| 0.357206702 | -0.900374224 | 0.367921133 | 0.809759811 |
| 0.169344505 | -0.900279851 | 0.367971341 | 0.809759811 |
| 0.114408077 | 0.900275081 | 0.367973879 | 0.809759811 |
| 2.559165951 | -0.900273217 | 0.36797487 | 0.809759811 |
| 0.135235933 | 0.90016347 | 0.368033263 | 0.809813966 |
| 0.118398889 | -0.900152097 | 0.368039315 | 0.809813966 |
| 1.563557775 | -0.899986621 | 0.368127371 | 0.809882303 |
| 0.205357189 | -0.899969986 | 0.368136223 | 0.809882303 |
| 0.301996662 | 0.899968348 | 0.368137095 | 0.809882303 |
| 2.566568005 | -0.899944006 | 0.36815005 | 0.809882303 |
| 0.347556512 | -0.899894785 | 0.368176246 | 0.809896109 |
| 0.13502899 | 0.899760591 | 0.368247671 | 0.810009403 |
| 0.24224162 | 0.899636446 | 0.368313755 | 0.810110936 |
| 0.429550915 | -0.899588466 | 0.368339297 | 0.810123291 |
| 0.202291243 | -0.89939594 | 0.368441801 | 0.810235509 |
| 0.610720368 | -0.899302752 | 0.368491422 | 0.810235509 |
| 0.750485949 | -0.899281819 | 0.368502569 | 0.810235509 |
| 1.184243319 | 0.899271229 | 0.368508208 | 0.810235509 |
| 0.251582676 | -0.899254803 | 0.368516955 | 0.810235509 |
| 0.377172279 | 0.899184959 | 0.36855415 | 0.810235509 |
| 0.505382874 | 0.899174448 | 0.368559749 | 0.810235509 |

| | | | |
|---|---|---|---|
| 1.553590851 | 0.899172875 | 0.368560586 | 0.810235509 |
| 0.498862796 | -0.899155813 | 0.368569672 | 0.810235509 |
| 0.359235633 | -0.899064498 | 0.368618307 | 0.810272286 |
| 0.233534529 | -0.899049566 | 0.36862626 | 0.810272286 |
| 0.200889053 | 0.898963813 | 0.368671936 | 0.810286809 |
| 0.262346177 | -0.89896233 | 0.368672726 | 0.810286809 |
| 0.263131886 | -0.898859036 | 0.36872775 | 0.810334689 |
| 1.067323423 | 0.898846606 | 0.368734372 | 0.810334689 |
| 0.090054932 | 0.898800898 | 0.368758722 | 0.810344401 |
| 0.314806458 | -0.898453529 | 0.36894381 | 0.810707313 |
| 1.691737206 | -0.898373302 | 0.368986565 | 0.810736367 |
| 0.433887627 | -0.898353886 | 0.368996913 | 0.810736367 |
| 2.557084712 | 0.898257566 | 0.36904825 | 0.810805346 |
| 0.119597588 | 0.898184518 | 0.369087186 | 0.810846535 |
| 0.176328309 | 0.898147566 | 0.369106883 | 0.810846535 |
| 0.449825529 | 0.898101228 | 0.369131584 | 0.810856986 |
| 0.269666082 | 0.898050024 | 0.369158881 | 0.810873138 |
| 0.720476483 | 0.897989964 | 0.3691909 | 0.81087913 |
| 1.987317745 | 0.897970088 | 0.369201497 | 0.81087913 |
| 0.973066616 | 0.897818431 | 0.369282357 | 0.811012913 |
| 0.839967268 | -0.897752594 | 0.369317463 | 0.811017013 |
| 0.45443567 | -0.897740114 | 0.369324118 | 0.811017013 |
| 0.182471267 | 0.897552976 | 0.369423918 | 0.811153309 |
| 0.239390503 | -0.897548911 | 0.369426087 | 0.811153309 |
| 0.456950168 | 0.897491576 | 0.369456667 | 0.811154618 |
| 1.009382341 | -0.897464149 | 0.369471295 | 0.811154618 |
| 0.335420825 | -0.897435579 | 0.369486534 | 0.811154618 |
| 0.369931363 | 0.897298562 | 0.369559623 | 0.811271269 |
| 0.287365694 | 0.897231336 | 0.369595487 | 0.8112795 |
| 1.380503338 | -0.897216728 | 0.369603281 | 0.8112795 |
| 0.068893058 | 0.897089477 | 0.369671173 | 0.811384721 |
| 0.832938968 | -0.897007557 | 0.369714885 | 0.811424682 |
| 0.091010054 | 0.896980552 | 0.369729295 | 0.811424682 |
| 0.209828422 | 0.896886637 | 0.369779412 | 0.811490868 |
| 0.560611417 | -0.896696792 | 0.369880733 | 0.811662169 |
| 0.566509476 | -0.896665574 | 0.369897396 | 0.811662169 |
| 0.269347653 | -0.896572641 | 0.369947002 | 0.811718474 |
| 0.15514649 | -0.896542701 | 0.369962985 | 0.811718474 |
| 0.403350357 | -0.896448167 | 0.370013452 | 0.811743186 |
| 1.488146382 | -0.896446806 | 0.370014178 | 0.811743186 |
| 0.77935761 | -0.896405817 | 0.370036062 | 0.811747394 |
| 0.592244283 | 0.896345136 | 0.370068459 | 0.811754135 |
| 0.222479016 | -0.896278094 | 0.370104256 | 0.811754135 |
| 1.471174034 | 0.89627456 | 0.370106143 | 0.811754135 |
| 0.57381504 | -0.896230447 | 0.370129698 | 0.811754135 |

| | | | |
|---|---|---|---|
| 0.554734455 | 0.896213098 | 0.370138962 | 0.811754135 |
| 0.094946683 | 0.895922282 | 0.370294273 | 0.811951929 |
| 0.585192816 | -0.895904877 | 0.370303569 | 0.811951929 |
| 1.565750594 | -0.895901902 | 0.370305158 | 0.811951929 |
| 2.573156376 | -0.895858827 | 0.370328166 | 0.811951929 |
| 1.11174226 | -0.895857262 | 0.370329002 | 0.811951929 |
| 0.368846322 | 0.895802012 | 0.370358515 | 0.811972851 |
| 0.282160815 | 0.895688831 | 0.370418977 | 0.812061619 |
| 0.218986398 | -0.89562682 | 0.370452107 | 0.812090459 |
| 0.164988156 | -0.895547006 | 0.37049475 | 0.812140152 |
| 1.526436768 | -0.895440877 | 0.370551457 | 0.812178616 |
| 0.148221832 | 0.895348021 | 0.370601078 | 0.812178616 |
| 0.318025232 | -0.895303952 | 0.370624628 | 0.812178616 |
| 0.194669075 | 0.895277994 | 0.370638501 | 0.812178616 |
| 1.166039822 | -0.895237185 | 0.370660311 | 0.812178616 |
| 1.074859428 | -0.89522132 | 0.37066879 | 0.812178616 |
| 0.301727154 | -0.895200175 | 0.370680091 | 0.812178616 |
| 0.140314641 | -0.895174022 | 0.370694069 | 0.812178616 |
| 0.446134268 | 0.895170847 | 0.370695766 | 0.812178616 |
| 0.074521838 | 0.895140371 | 0.370712055 | 0.812178616 |
| 2.612910076 | 0.89497685 | 0.370799463 | 0.812221696 |
| 0.563706827 | -0.894968011 | 0.370804189 | 0.812221696 |
| 0.45739825 | -0.894958957 | 0.370809029 | 0.812221696 |
| 0.430466697 | -0.894902292 | 0.370839321 | 0.812221696 |
| 0.228052733 | 0.894888937 | 0.370846461 | 0.812221696 |
| 0.705623518 | 0.894861434 | 0.370861165 | 0.812221696 |
| 3.248472876 | 0.894841996 | 0.370871557 | 0.812221696 |
| 0.293387379 | 0.894697099 | 0.37094903 | 0.812347606 |
| 0.097942955 | -0.894488738 | 0.371060453 | 0.812547848 |
| 1.226992688 | 0.894443971 | 0.371084395 | 0.812556513 |
| 0.229847423 | -0.89430114 | 0.37116079 | 0.812652869 |
| 2.047297105 | 0.894286961 | 0.371168375 | 0.812652869 |
| 0.229099234 | -0.894146056 | 0.37124375 | 0.812734165 |
| 0.593827398 | -0.894142813 | 0.371245485 | 0.812734165 |
| 0.373313475 | -0.894027332 | 0.371307267 | 0.812825654 |
| 0.255459031 | -0.893950977 | 0.371348121 | 0.812827821 |
| 3.183828913 | -0.893950754 | 0.371348241 | 0.812827821 |
| 0.242109859 | -0.89388818 | 0.371381723 | 0.812857347 |
| 0.152768769 | -0.893783376 | 0.371437805 | 0.812936335 |
| 0.171523972 | -0.893388315 | 0.371649258 | 0.813355342 |
| 0.345515941 | -0.893232661 | 0.371732591 | 0.813477518 |
| 0.793360722 | -0.893208393 | 0.371745585 | 0.813477518 |
| 1.077409635 | 0.893171929 | 0.371765108 | 0.813477518 |
| 0.438042917 | -0.893108993 | 0.371798808 | 0.813507476 |
| 0.24622057 | -0.892987989 | 0.371863605 | 0.81360547 |

| | | | |
|---|---|---|---|
| 0.227822307 | 0.892861407 | 0.371931396 | 0.813710004 |
| 0.25335254 | 0.892812769 | 0.371957447 | 0.813723212 |
| 2.042765585 | -0.892741133 | 0.371995817 | 0.813763367 |
| 0.284325029 | -0.892634432 | 0.372052974 | 0.813806682 |
| 0.427442645 | -0.892629437 | 0.37205565 | 0.813806682 |
| 0.535169981 | 0.89254065 | 0.372103215 | 0.813866937 |
| 0.491785382 | 0.892483098 | 0.372134048 | 0.813890593 |
| 0.500890683 | 0.892343774 | 0.372208698 | 0.813959171 |
| 0.13024916 | 0.892292754 | 0.372236037 | 0.813959171 |
| 2.607110104 | -0.892281058 | 0.372242304 | 0.813959171 |
| 3.235226337 | -0.892275127 | 0.372245483 | 0.813959171 |
| 1.490927229 | 0.892210496 | 0.372280117 | 0.813991127 |
| 0.216512933 | 0.89197825 | 0.372404591 | 0.814173675 |
| 0.131808687 | -0.891966929 | 0.372410659 | 0.814173675 |
| 0.436752866 | -0.891942635 | 0.372423681 | 0.814173675 |
| 3.240807414 | 0.891741118 | 0.372531709 | 0.814346362 |
| 0.256922962 | 0.891695296 | 0.372556276 | 0.814346362 |
| 0.29319783 | 0.891683202 | 0.37256276 | 0.814346362 |
| 2.54397731 | -0.891637991 | 0.372587 | 0.814355566 |
| 2.51788986 | 0.891450806 | 0.372687372 | 0.81453116 |
| 0.421752703 | 0.891364153 | 0.372733842 | 0.814588935 |
| 0.270868003 | -0.89128925 | 0.372774014 | 0.814603745 |
| 0.58369475 | -0.891231772 | 0.372804843 | 0.814603745 |
| 3.229428265 | -0.891186159 | 0.372829308 | 0.814603745 |
| 0.499525536 | -0.891175438 | 0.372835059 | 0.814603745 |
| 0.186792532 | 0.891130919 | 0.372858939 | 0.814603745 |
| 1.992664372 | 0.891127391 | 0.372860832 | 0.814603745 |
| 2.039815635 | -0.891042572 | 0.372906332 | 0.814635169 |
| 0.252999324 | 0.891025878 | 0.372915287 | 0.814635169 |
| 1.089954833 | 0.890839561 | 0.373015248 | 0.814802652 |
| 0.711543677 | 0.890801607 | 0.373035613 | 0.814802652 |
| 2.07213865 | -0.890737038 | 0.37307026 | 0.814802652 |
| 3.25411459 | 0.89069971 | 0.373090291 | 0.814802652 |
| 0.518884657 | -0.890696229 | 0.373092158 | 0.814802652 |
| 0.487689046 | 0.890644471 | 0.373119934 | 0.814819544 |
| 2.052873935 | -0.890421624 | 0.373239535 | 0.815036953 |
| 2.661335776 | 0.8903111 | 0.373298863 | 0.815122726 |
| 0.234414308 | 0.89018646 | 0.373365774 | 0.815169172 |
| 0.414855357 | 0.890114701 | 0.3734043 | 0.815169172 |
| 1.989506129 | -0.890092493 | 0.373416224 | 0.815169172 |
| 0.115552367 | 0.890071887 | 0.373427287 | 0.815169172 |
| 0.24707205 | 0.890049043 | 0.373439553 | 0.815169172 |
| 0.250493373 | 0.890047409 | 0.37344043 | 0.815169172 |
| 0.179523478 | 0.889914633 | 0.373511726 | 0.81525871 |
| 0.534821314 | -0.889893658 | 0.37352299 | 0.81525871 |

| | | | |
|---|---|---|---|
| 0.780049022 | -0.889858996 | 0.373541603 | 0.81525871 |
| 0.286446991 | -0.88977846 | 0.373584855 | 0.815309341 |
| 2.602665844 | -0.889556617 | 0.37370401 | 0.815474208 |
| 0.190562069 | -0.889514367 | 0.373726706 | 0.815474208 |
| 0.195151889 | -0.889475975 | 0.37374733 | 0.815474208 |
| 2.050217078 | -0.889467427 | 0.373751922 | 0.815474208 |
| 0.282718111 | -0.889451117 | 0.373760684 | 0.815474208 |
| 0.21912161 | -0.889373205 | 0.37380254 | 0.815521769 |
| 0.655363601 | 0.889317667 | 0.373832379 | 0.815543107 |
| 0.19585882 | -0.889128894 | 0.373933812 | 0.815661933 |
| 0.876767788 | 0.889085757 | 0.373956993 | 0.815661933 |
| 1.136811978 | 0.889071255 | 0.373964786 | 0.815661933 |
| 0.588017883 | -0.889051843 | 0.373975218 | 0.815661933 |
| 0.858321864 | 0.889029631 | 0.373987155 | 0.815661933 |
| 0.157876914 | 0.888904292 | 0.374054519 | 0.815765093 |
| 1.180216274 | -0.888843789 | 0.374087039 | 0.815783853 |
| 0.174963386 | 0.888760649 | 0.374131729 | 0.815783853 |
| 0.20435917 | -0.8887569 | 0.374133744 | 0.815783853 |
| 3.231867157 | -0.888697132 | 0.374165873 | 0.815783853 |
| 3.235146227 | -0.888612337 | 0.374211458 | 0.815783853 |
| 0.724743262 | 0.888598431 | 0.374218935 | 0.815783853 |
| 0.132487122 | 0.888580093 | 0.374228794 | 0.815783853 |
| 1.582269917 | -0.888543324 | 0.374248562 | 0.815783853 |
| 1.582269917 | -0.888543324 | 0.374248562 | 0.815783853 |
| 0.535767337 | 0.888515046 | 0.374263766 | 0.815783853 |
| 0.413984205 | -0.888475134 | 0.374285226 | 0.815786893 |
| 0.560022556 | 0.888361669 | 0.374346237 | 0.815865122 |
| 0.479085671 | -0.888313141 | 0.374372333 | 0.815865122 |
| 2.529911295 | -0.888263138 | 0.374399223 | 0.815865122 |
| 0.355301186 | 0.888239261 | 0.374412064 | 0.815865122 |
| 0.382683146 | -0.888197057 | 0.374434761 | 0.815865122 |
| 0.30476519 | 0.888184497 | 0.374441517 | 0.815865122 |
| 0.802572836 | 0.888087537 | 0.374493666 | 0.815935024 |
| 0.166421237 | 0.888013602 | 0.374533435 | 0.815977944 |
| 0.215927774 | -0.887932197 | 0.374577224 | 0.81602962 |
| 0.250426841 | -0.887817615 | 0.374638866 | 0.816108781 |
| 0.182802361 | -0.887790031 | 0.374653706 | 0.816108781 |
| 0.167531771 | 0.88757999 | 0.374766721 | 0.81630689 |
| 0.209577052 | 0.887546379 | 0.374784808 | 0.81630689 |
| 0.293044026 | 0.887341378 | 0.374895134 | 0.816460563 |
| 0.212031287 | 0.887322434 | 0.374905331 | 0.816460563 |
| 1.036911275 | 0.887303344 | 0.374915606 | 0.816460563 |
| 1.240170341 | 0.887176432 | 0.374983919 | 0.816565593 |
| 0.206661449 | -0.887133176 | 0.375007205 | 0.816572564 |
| 0.19408347 | -0.88695872 | 0.375101126 | 0.816709745 |

| | | | |
| --- | --- | --- | --- |
| 0.254529152 | 0.886941534 | 0.375110379 | 0.816709745 |
| 0.989109919 | -0.886878235 | 0.375144461 | 0.816740214 |
| 0.142563964 | 0.886809688 | 0.375181371 | 0.816776835 |
| 0.164652155 | 0.886681567 | 0.375250365 | 0.816883297 |
| 0.386520666 | -0.886551907 | 0.375320197 | 0.81699157 |
| 0.232624227 | 0.886512146 | 0.375341612 | 0.816994446 |
| 2.605633934 | 0.886424573 | 0.375388783 | 0.817036768 |
| 0.259614674 | 0.88637246 | 0.375416855 | 0.817036768 |
| 0.101616665 | 0.886361575 | 0.375422718 | 0.817036768 |
| 0.651597795 | -0.886326827 | 0.375441437 | 0.817036768 |
| 0.442043099 | -0.885960977 | 0.375638556 | 0.817351193 |
| 1.164858041 | -0.885960001 | 0.375639082 | 0.817351193 |
| 0.618550752 | -0.885946737 | 0.375646229 | 0.817351193 |
| 1.051550066 | 0.885797287 | 0.375726772 | 0.817465102 |
| 0.058221567 | 0.885751857 | 0.375751258 | 0.817465102 |
| 0.170507731 | -0.88573768 | 0.375758899 | 0.817465102 |
| 0.319171743 | -0.88556911 | 0.375849763 | 0.81752794 |
| 0.16249646 | -0.885540392 | 0.375865245 | 0.81752794 |
| 0.074342112 | -0.88550779 | 0.37588282 | 0.81752794 |
| 0.602287398 | -0.885500496 | 0.375886752 | 0.81752794 |
| 0.181417513 | -0.88546637 | 0.37590515 | 0.81752794 |
| 0.71805355 | -0.885414354 | 0.375933194 | 0.81752794 |
| 0.241746051 | 0.88541206 | 0.37593443 | 0.81752794 |
| 0.18334236 | -0.885385701 | 0.375948642 | 0.81752794 |
| 2.010912189 | 0.885174167 | 0.376062703 | 0.817697755 |
| 0.985708515 | 0.885166279 | 0.376066957 | 0.817697755 |
| 0.660698913 | -0.88510501 | 0.376099998 | 0.817703551 |
| 0.40192651 | -0.885086749 | 0.376109846 | 0.817703551 |
| 0.085500915 | 0.884970102 | 0.376172757 | 0.817796597 |
| 2.527390301 | -0.88487162 | 0.376225876 | 0.817827232 |
| 0.11269649 | 0.884869391 | 0.376227078 | 0.817827232 |
| 0.385630351 | -0.884814179 | 0.376256861 | 0.817848247 |
| 0.246987483 | 0.884742585 | 0.376295482 | 0.81788847 |
| 0.985181746 | -0.884682029 | 0.376328151 | 0.817915751 |
| 0.100236134 | 0.884519303 | 0.376415947 | 0.818062838 |
| 0.684535937 | 0.884433274 | 0.376462368 | 0.818119993 |
| 0.472273765 | -0.884115632 | 0.376633796 | 0.81844879 |
| 0.36257016 | -0.883975203 | 0.376709599 | 0.818518774 |
| 0.260572646 | 0.883913974 | 0.376742653 | 0.818518774 |
| 1.979560427 | 0.88391256 | 0.376743417 | 0.818518774 |
| 0.185806336 | -0.883890158 | 0.376755511 | 0.818518774 |
| 0.316231949 | -0.883861319 | 0.37677108 | 0.818518774 |
| 0.465968645 | 0.883832218 | 0.376786792 | 0.818518774 |
| 2.588589949 | -0.883697553 | 0.376859502 | 0.818520161 |
| 2.02362394 | -0.88365684 | 0.376881486 | 0.818520161 |

| | | | |
|---|---|---|---|
| 0.211009852 | 0.883630864 | 0.376895512 | 0.818520161 |
| 0.15776568 | -0.883628659 | 0.376896703 | 0.818520161 |
| 0.200785651 | 0.883612637 | 0.376905355 | 0.818520161 |
| 1.160343311 | 0.88360733 | 0.376908221 | 0.818520161 |
| 0.778007045 | -0.88352405 | 0.376953194 | 0.818574105 |
| 1.68889065 | 0.883446149 | 0.376995266 | 0.818590504 |
| 0.205414185 | 0.883435508 | 0.377001013 | 0.818590504 |
| 0.133187926 | 0.883274945 | 0.377087738 | 0.818690461 |
| 1.081935445 | -0.883251436 | 0.377100437 | 0.818690461 |
| 0.206627966 | 0.883238441 | 0.377107456 | 0.818690461 |
| 0.175877702 | 0.883025873 | 0.377222293 | 0.818876561 |
| 1.636694419 | -0.883005205 | 0.377233459 | 0.818876561 |
| 0.624213221 | 0.882893827 | 0.377293639 | 0.818950375 |
| 0.13554008 | 0.882844806 | 0.377320128 | 0.818950375 |
| 0.264035333 | 0.882754099 | 0.377369146 | 0.818950375 |
| 0.361755979 | 0.882753506 | 0.377369466 | 0.818950375 |
| 0.61284358 | -0.882657152 | 0.37742154 | 0.818950375 |
| 0.129087822 | 0.882652038 | 0.377424303 | 0.818950375 |
| 0.335630147 | -0.882628652 | 0.377436943 | 0.818950375 |
| 0.074225384 | -0.882595126 | 0.377455063 | 0.818950375 |
| 2.052997535 | -0.882581047 | 0.377462673 | 0.818950375 |
| 0.708796256 | 0.882562135 | 0.377472894 | 0.818950375 |
| 0.157865193 | -0.882496021 | 0.37750863 | 0.818950375 |
| 1.237938805 | -0.882495018 | 0.377509173 | 0.818950375 |
| 0.193020282 | 0.882357973 | 0.377583255 | 0.819067384 |
| 0.259052468 | 0.88229878 | 0.377615256 | 0.8190931 |
| 0.200906766 | -0.882231066 | 0.377651865 | 0.81912881 |
| 0.643879482 | 0.882066885 | 0.377740638 | 0.819277653 |
| 0.355285844 | 0.881929221 | 0.377815084 | 0.819368664 |
| 0.174610289 | -0.881914757 | 0.377822906 | 0.819368664 |
| 0.177159433 | 0.881817497 | 0.377875508 | 0.819435274 |
| 0.210108529 | -0.881779696 | 0.377895954 | 0.819435274 |
| 0.743769506 | -0.881746177 | 0.377914084 | 0.819435274 |
| 0.717491279 | 0.881624906 | 0.377979682 | 0.819464907 |
| 2.180409407 | 0.881614661 | 0.377985224 | 0.819464907 |
| 0.117465008 | 0.881603144 | 0.377991454 | 0.819464907 |
| 0.353575864 | 0.881571874 | 0.37800837 | 0.819464907 |
| 0.737540592 | 0.881506705 | 0.378043626 | 0.81947103 |
| 1.206494368 | -0.881492141 | 0.378051506 | 0.81947103 |
| 0.261249267 | -0.881365677 | 0.378119929 | 0.819546942 |
| 0.578442212 | -0.881346191 | 0.378130472 | 0.819546942 |
| 1.581439766 | -0.88131565 | 0.378146998 | 0.819546942 |
| 0.252506537 | 0.881088059 | 0.37827016 | 0.819715689 |
| 0.07944023 | 0.881068327 | 0.378280839 | 0.819715689 |
| 1.102185275 | -0.881008241 | 0.37831336 | 0.819715689 |

| | | | |
|---|---|---|---|
| 0.190241978 | -0.880992583 | 0.378321834 | 0.819715689 |
| 0.493226869 | 0.880985505 | 0.378325665 | 0.819715689 |
| 0.286337778 | -0.88089611 | 0.378374053 | 0.819737813 |
| 0.368795921 | -0.880892144 | 0.3783762 | 0.819737813 |
| 0.611175751 | -0.880821024 | 0.378414699 | 0.819743874 |
| 0.70259208 | -0.880812485 | 0.378419321 | 0.819743874 |
| 0.191714453 | 0.880774078 | 0.378440112 | 0.819745237 |
| 0.186627844 | 0.880554503 | 0.378558993 | 0.819942379 |
| 1.145098744 | -0.880531483 | 0.378571458 | 0.819942379 |
| 0.413670715 | -0.88045075 | 0.378615174 | 0.819993381 |
| 2.091564257 | -0.880376304 | 0.378655489 | 0.820037012 |
| 1.115705839 | -0.880284952 | 0.378704963 | 0.820097041 |
| 0.419873644 | 0.880248826 | 0.378724528 | 0.820097041 |
| 0.399708902 | -0.880213393 | 0.37874372 | 0.820097041 |
| 0.188578527 | 0.880124697 | 0.378791761 | 0.820157388 |
| 0.12770929 | 0.880070272 | 0.378821243 | 0.820177543 |
| 0.15111265 | 0.8799759 | 0.378872366 | 0.82024455 |
| 0.299413251 | 0.879850171 | 0.378940481 | 0.820348335 |
| 0.746966833 | -0.879770829 | 0.378983471 | 0.820397718 |
| 0.43690674 | 0.879686951 | 0.37902892 | 0.820452422 |
| 0.736534331 | -0.879562507 | 0.379096358 | 0.820520525 |
| 0.172601656 | 0.879461892 | 0.379150887 | 0.820520525 |
| 2.021913549 | -0.879454544 | 0.379154869 | 0.820520525 |
| 1.15940549 | 0.879431955 | 0.379167112 | 0.820520525 |
| 0.090913287 | 0.879424528 | 0.379171138 | 0.820520525 |
| 0.222148657 | -0.879367189 | 0.379202216 | 0.820520525 |
| 0.325934636 | 0.879342898 | 0.379215383 | 0.820520525 |
| 0.4956769 | -0.879331003 | 0.379221831 | 0.820520525 |
| 0.200268756 | -0.879292931 | 0.379242468 | 0.820521512 |
| 0.193024488 | -0.879199844 | 0.379292929 | 0.820587022 |
| 1.054776717 | 0.878887803 | 0.379462113 | 0.82088541 |
| 0.33212327 | 0.878870988 | 0.37947123 | 0.82088541 |
| 0.475718925 | 0.878825503 | 0.379495896 | 0.820895092 |
| 1.133656777 | 0.878761312 | 0.379530707 | 0.820926717 |
| 0.696906443 | 0.878663963 | 0.379583503 | 0.820997238 |
| 0.642817976 | 0.878608332 | 0.379613676 | 0.821013499 |
| 1.103811737 | 0.878575642 | 0.379631408 | 0.821013499 |
| 2.031979755 | 0.87849319 | 0.379676132 | 0.821041283 |
| 2.038256425 | -0.878436565 | 0.379706848 | 0.821041283 |
| 3.229093552 | -0.878401998 | 0.3797256 | 0.821041283 |
| 0.151398286 | -0.878393713 | 0.379730095 | 0.821041283 |
| 0.228632799 | 0.878325281 | 0.37976722 | 0.821041283 |
| 0.146719886 | 0.878298359 | 0.379781826 | 0.821041283 |
| 3.251951945 | 0.878291381 | 0.379785612 | 0.821041283 |
| 0.338242184 | -0.878231656 | 0.379818016 | 0.821050668 |

| | | | |
|---|---|---|---|
| 2.50663672 | 0.87820894 | 0.379830341 | 0.821050668 |
| 0.31207955 | 0.878159111 | 0.379857378 | 0.821065459 |
| 0.534562904 | 0.878037672 | 0.379923275 | 0.821160466 |
| 3.238005368 | -0.878003672 | 0.379941726 | 0.821160466 |
| 1.099764508 | -0.87790637 | 0.379994532 | 0.82119185 |
| 3.23615811 | -0.877872751 | 0.380012778 | 0.82119185 |
| 0.188326844 | -0.877837844 | 0.380031724 | 0.82119185 |
| 0.411341094 | -0.877820409 | 0.380041187 | 0.82119185 |
| 0.138592818 | 0.877790844 | 0.380057234 | 0.82119185 |
| 0.112096855 | 0.877401347 | 0.380268682 | 0.821584331 |
| 1.144610549 | -0.877381803 | 0.380279294 | 0.821584331 |
| 1.001956631 | 0.877230932 | 0.380361219 | 0.821717663 |
| 2.519245766 | 0.876979468 | 0.38049779 | 0.821969032 |
| 0.647953424 | -0.876918431 | 0.380530945 | 0.82199698 |
| 0.38031855 | -0.876758127 | 0.380618027 | 0.822141409 |
| 0.32472037 | -0.876671022 | 0.380665351 | 0.822199948 |
| 2.595749888 | -0.876589052 | 0.380709888 | 0.82222962 |
| 2.126801618 | 0.87656067 | 0.380725309 | 0.82222962 |
| 0.43978982 | 0.876534081 | 0.380739757 | 0.82222962 |
| 0.143096214 | -0.876456188 | 0.380782084 | 0.822277352 |
| 0.554807157 | -0.876389837 | 0.380818142 | 0.822303595 |
| 0.31499561 | 0.87632884 | 0.380851291 | 0.822303595 |
| 0.243438541 | -0.876308677 | 0.380862249 | 0.822303595 |
| 0.907458684 | 0.876284965 | 0.380875137 | 0.822303595 |
| 0.358546213 | -0.876091908 | 0.380980072 | 0.822359387 |
| 0.255494331 | 0.876089159 | 0.380981566 | 0.822359387 |
| 0.604051168 | 0.876030206 | 0.381013613 | 0.822359387 |
| 0.671117892 | -0.87601537 | 0.381021678 | 0.822359387 |
| 0.324375156 | -0.875997296 | 0.381031504 | 0.822359387 |
| 0.255601905 | -0.875996143 | 0.381032131 | 0.822359387 |
| 1.979388923 | 0.875976955 | 0.381042562 | 0.822359387 |
| 0.57108604 | -0.875926987 | 0.381069728 | 0.822374362 |
| 1.718467237 | -0.875860145 | 0.381106068 | 0.822393207 |
| 0.324900967 | -0.875757458 | 0.381161902 | 0.822393207 |
| 0.164138873 | 0.875756407 | 0.381162473 | 0.822393207 |
| 0.120530159 | 0.875719873 | 0.381182339 | 0.822393207 |
| 0.092336985 | -0.875701436 | 0.381192364 | 0.822393207 |
| 0.557120141 | 0.875687721 | 0.381199822 | 0.822393207 |
| 3.211965859 | -0.875585684 | 0.381255311 | 0.822402966 |
| 1.143467045 | -0.87557626 | 0.381260436 | 0.822402966 |
| 0.592551944 | 0.875470996 | 0.381317685 | 0.822402966 |
| 0.301898031 | 0.8754486 | 0.381329866 | 0.822402966 |
| 3.239009549 | 0.875447497 | 0.381330466 | 0.822402966 |
| 0.367907174 | 0.875434332 | 0.381337626 | 0.822402966 |
| 0.663814891 | -0.875317389 | 0.381401235 | 0.822402966 |

| | | | |
|---|---|---|---|
| 0.293765769 | 0.875211907 | 0.381458616 | 0.822402966 |
| 0.374676963 | 0.875195884 | 0.381467333 | 0.822402966 |
| 0.158731762 | -0.87518092 | 0.381475473 | 0.822402966 |
| 0.167378771 | 0.875040031 | 0.381552125 | 0.822402966 |
| 1.469896081 | -0.875020853 | 0.381562559 | 0.822402966 |
| 1.047383786 | 0.874968329 | 0.381591139 | 0.822402966 |
| 0.106512032 | 0.87496452 | 0.381593211 | 0.822402966 |
| 0.108977718 | -0.874959803 | 0.381595778 | 0.822402966 |
| 1.591963278 | -0.874951956 | 0.381600047 | 0.822402966 |
| 1.165211072 | 0.874949995 | 0.381601114 | 0.822402966 |
| 0.291675612 | 0.874932741 | 0.381610503 | 0.822402966 |
| 0.379367736 | -0.874930918 | 0.381611495 | 0.822402966 |
| 1.478067813 | 0.874816185 | 0.381673929 | 0.822402966 |
| 0.645745802 | -0.874815241 | 0.381674443 | 0.822402966 |
| 0.655881433 | 0.874805251 | 0.381679879 | 0.822402966 |
| 0.761269462 | -0.874752492 | 0.381708592 | 0.822402966 |
| 0.367745546 | -0.874741018 | 0.381714836 | 0.822402966 |
| 1.609191366 | -0.874694698 | 0.381740046 | 0.822402966 |
| 0.151584227 | -0.874513087 | 0.381838896 | 0.822402966 |
| 0.564260464 | -0.874485799 | 0.381853751 | 0.822402966 |
| 0.564260464 | -0.874485799 | 0.381853751 | 0.822402966 |
| 0.564260464 | -0.874485799 | 0.381853751 | 0.822402966 |
| 0.564260464 | -0.874485799 | 0.381853751 | 0.822402966 |
| 0.425212266 | 0.874386244 | 0.381907946 | 0.822402966 |
| 2.590148459 | 0.874375121 | 0.381914002 | 0.822402966 |
| 0.661781209 | -0.874374267 | 0.381914467 | 0.822402966 |
| 1.641602192 | -0.874314869 | 0.381946804 | 0.822402966 |
| 3.247967986 | -0.874314474 | 0.381947019 | 0.822402966 |
| 0.152580801 | 0.874273181 | 0.381969501 | 0.822402966 |
| 0.200287306 | -0.87421512 | 0.382001114 | 0.822402966 |
| 1.221279809 | -0.874186997 | 0.382016426 | 0.822402966 |
| 1.137172149 | 0.874132744 | 0.382045967 | 0.822402966 |
| 0.531008053 | -0.874128779 | 0.382048127 | 0.822402966 |
| 0.268504223 | -0.874116179 | 0.382054988 | 0.822402966 |
| 0.263179885 | -0.874086308 | 0.382071253 | 0.822402966 |
| 1.221915369 | -0.874081041 | 0.382074121 | 0.822402966 |
| 0.533089452 | 0.873972463 | 0.38213325 | 0.822486696 |
| 1.641952863 | 0.873888167 | 0.38217916 | 0.822541966 |
| 0.215667752 | -0.873795129 | 0.382229833 | 0.822577215 |
| 1.087131746 | 0.873758613 | 0.382249724 | 0.822577215 |
| 0.814475461 | 0.87371949 | 0.382271034 | 0.822577215 |
| 0.613944175 | -0.873674166 | 0.382295724 | 0.822577215 |
| 0.631125029 | -0.873656292 | 0.38230546 | 0.822577215 |
| 0.414790988 | -0.873635242 | 0.382316927 | 0.822577215 |
| 1.160804508 | 0.873596281 | 0.382338152 | 0.822579352 |

| | | | |
| --- | --- | --- | --- |
| 0.477635137 | 0.873557525 | 0.382359266 | 0.82258125 |
| 0.505835714 | -0.873462479 | 0.382411049 | 0.822627622 |
| 0.313374852 | 0.873433447 | 0.382426867 | 0.822627622 |
| 3.235141379 | -0.873399684 | 0.382445263 | 0.822627622 |
| 0.270540876 | 0.873334113 | 0.382480992 | 0.822627622 |
| 0.590589221 | -0.873303674 | 0.382497579 | 0.822627622 |
| 0.658233803 | 0.873294524 | 0.382502565 | 0.822627622 |
| 0.143319253 | 0.873236892 | 0.38253397 | 0.822627622 |
| 0.115893135 | -0.873184254 | 0.382562656 | 0.822627622 |
| 0.066859 | 0.873160397 | 0.382575658 | 0.822627622 |
| 2.544549917 | 0.873012967 | 0.38265601 | 0.822627622 |
| 1.208334891 | -0.872987448 | 0.382669919 | 0.822627622 |
| 2.088106759 | -0.872968678 | 0.38268015 | 0.822627622 |
| 0.165407569 | -0.872956863 | 0.38268659 | 0.822627622 |
| 2.105075833 | -0.872954626 | 0.38268781 | 0.822627622 |
| 0.574837606 | 0.872922252 | 0.382705457 | 0.822627622 |
| 0.19691484 | 0.872875923 | 0.382730711 | 0.822627622 |
| 0.271147186 | -0.872850613 | 0.382744508 | 0.822627622 |
| 0.469215638 | 0.872847885 | 0.382745995 | 0.822627622 |
| 0.764404313 | 0.872749609 | 0.382799571 | 0.822627622 |
| 0.93046452 | -0.872743622 | 0.382802835 | 0.822627622 |
| 0.093385778 | -0.872738347 | 0.382805711 | 0.822627622 |
| 0.098363576 | 0.87265867 | 0.382849151 | 0.822642902 |
| 0.664567208 | -0.872635423 | 0.382861827 | 0.822642902 |
| 0.119487383 | -0.872611967 | 0.382874615 | 0.822642902 |
| 0.496144583 | -0.872576865 | 0.382893755 | 0.822642902 |
| 0.084290941 | 0.872489129 | 0.382941596 | 0.822664592 |
| 0.430664501 | 0.872484138 | 0.382944318 | 0.822664592 |
| 1.154821917 | -0.872220871 | 0.383087896 | 0.822929554 |
| 0.34082684 | -0.872153832 | 0.383124462 | 0.822930494 |
| 2.112960318 | 0.872145854 | 0.383128814 | 0.822930494 |
| 0.466496161 | 0.871999246 | 0.383208789 | 0.823030091 |
| 1.470971177 | -0.871986635 | 0.383215669 | 0.823030091 |
| 0.199966848 | -0.871920542 | 0.383251727 | 0.823062269 |
| 1.317866334 | 0.871884962 | 0.383271138 | 0.823062269 |
| 2.585109652 | 0.871735927 | 0.383352456 | 0.823192361 |
| 0.488355974 | -0.871678503 | 0.383383791 | 0.823192361 |
| 0.289579551 | 0.871662621 | 0.383392458 | 0.823192361 |
| 0.493451337 | -0.871570227 | 0.383442879 | 0.823257146 |
| 0.146377251 | 0.871487897 | 0.383487811 | 0.823306332 |
| 0.222392665 | -0.871454045 | 0.383506287 | 0.823306332 |
| 3.237039907 | -0.871389618 | 0.383541453 | 0.823338352 |
| 0.104033615 | 0.871315173 | 0.383582088 | 0.823358738 |
| 1.104159245 | 0.871298021 | 0.383591451 | 0.823358738 |
| 0.418220431 | 0.871186857 | 0.383652135 | 0.823407837 |

| | | | |
|---|---|---|---|
| 0.443140911 | -0.87116803 | 0.383662413 | 0.823407837 |
| 0.591850115 | -0.871138796 | 0.383678373 | 0.823407837 |
| 0.414893079 | -0.871059895 | 0.38372145 | 0.823407837 |
| 1.022566437 | 0.871033398 | 0.383735918 | 0.823407837 |
| 1.190254425 | -0.870990512 | 0.383759333 | 0.823407837 |
| 0.408747284 | -0.870965705 | 0.383772879 | 0.823407837 |
| 0.11407985 | -0.870959362 | 0.383776342 | 0.823407837 |
| 0.562050209 | -0.870918269 | 0.383798781 | 0.823412529 |
| 2.565914458 | -0.870861804 | 0.383829615 | 0.823435229 |
| 0.637717478 | -0.870746235 | 0.383892727 | 0.823527173 |
| 1.442341846 | 0.870656546 | 0.383941711 | 0.823588799 |
| 0.503127593 | -0.87057652 | 0.383985422 | 0.823624362 |
| 0.432335457 | 0.870552018 | 0.383998805 | 0.823624362 |
| 0.523218367 | -0.87048325 | 0.384036369 | 0.823635262 |
| 0.510517478 | -0.870434794 | 0.384062839 | 0.823635262 |
| 2.649275235 | -0.870431462 | 0.38406466 | 0.823635262 |
| 0.167137702 | -0.870347081 | 0.384110757 | 0.823690673 |
| 2.021627522 | 0.870246958 | 0.384165459 | 0.823757203 |
| 0.403782995 | -0.870215941 | 0.384182406 | 0.823757203 |
| 2.525540518 | -0.870141969 | 0.384222824 | 0.823757203 |
| 2.525540518 | -0.870141969 | 0.384222824 | 0.823757203 |
| 0.524923546 | 0.870009852 | 0.38429502 | 0.823784337 |
| 0.099164236 | 0.869968455 | 0.384317643 | 0.823784337 |
| 0.448353863 | -0.869956605 | 0.38432412 | 0.823784337 |
| 0.288249516 | 0.869939233 | 0.384333613 | 0.823784337 |
| 1.59844174 | 0.869933426 | 0.384336787 | 0.823784337 |
| 0.119325974 | 0.86989036 | 0.384360324 | 0.823791358 |
| 0.226177788 | 0.869796951 | 0.384411378 | 0.823818855 |
| 0.214892171 | 0.869792743 | 0.384413678 | 0.823818855 |
| 1.147116483 | 0.869696156 | 0.384466474 | 0.823852243 |
| 0.395473953 | 0.869646849 | 0.384493427 | 0.823852243 |
| 0.17245698 | 0.869641139 | 0.384496548 | 0.823852243 |
| 0.444839824 | -0.869615966 | 0.38451031 | 0.823852243 |
| 0.178862129 | 0.86950209 | 0.384572565 | 0.823857312 |
| 0.419443397 | -0.869497632 | 0.384575002 | 0.823857312 |
| 0.271641339 | 0.869495618 | 0.384576104 | 0.823857312 |
| 0.274847367 | -0.869463384 | 0.384593728 | 0.823857312 |
| 0.276941553 | 0.869394782 | 0.384631236 | 0.823891177 |
| 0.171850004 | -0.86930705 | 0.384679208 | 0.823891177 |
| 3.240705126 | -0.869276626 | 0.384695844 | 0.823891177 |
| 0.814533629 | -0.869254375 | 0.384708012 | 0.823891177 |
| 0.524344633 | -0.869249174 | 0.384710856 | 0.823891177 |
| 0.182729025 | 0.869116672 | 0.384783319 | 0.824002959 |
| 2.028409751 | 0.868986143 | 0.38485471 | 0.824083768 |
| 0.11022413 | 0.868973562 | 0.384861592 | 0.824083768 |

| | | | |
| --- | --- | --- | --- |
| 0.18040966 | 0.868875957 | 0.384914981 | 0.824122186 |
| 0.649772874 | -0.86886665 | 0.384920073 | 0.824122186 |
| 0.571419458 | 0.868760333 | 0.384978233 | 0.824203308 |
| 0.204629824 | 0.86867186 | 0.385026637 | 0.824263532 |
| 0.247677544 | -0.868541513 | 0.385097957 | 0.824329692 |
| 0.501980099 | -0.868522678 | 0.385108263 | 0.824329692 |
| 0.422365169 | -0.868504216 | 0.385118365 | 0.824329692 |
| 0.47224871 | -0.86843461 | 0.385156455 | 0.824367821 |
| 0.369378993 | -0.86813551 | 0.385320153 | 0.824658643 |
| 0.519499429 | -0.86811223 | 0.385332896 | 0.824658643 |
| 0.081714409 | -0.867955921 | 0.385418464 | 0.824798352 |
| 3.241573087 | -0.867907455 | 0.385444998 | 0.824811722 |
| 0.388304789 | 0.867819367 | 0.385493226 | 0.824871511 |
| 0.371357855 | 0.867653942 | 0.385583807 | 0.824960662 |
| 0.392582375 | 0.867627505 | 0.385598284 | 0.824960662 |
| 0.270365057 | -0.8676091 | 0.385608363 | 0.824960662 |
| 1.052735354 | 0.867595062 | 0.385616051 | 0.824960662 |
| 0.437566992 | -0.867505682 | 0.385665 | 0.82502197 |
| 0.346097262 | 0.8673702 | 0.385739204 | 0.825110105 |
| 2.015736986 | 0.867356356 | 0.385746787 | 0.825110105 |
| 1.66851706 | 0.867288251 | 0.385784092 | 0.825141141 |
| 1.015591593 | -0.867255768 | 0.385801886 | 0.825141141 |
| 1.074313173 | 0.867158411 | 0.38585522 | 0.8252118 |
| 0.303634937 | 0.866971014 | 0.385957892 | 0.825387963 |
| 0.10826268 | 0.866859608 | 0.386018937 | 0.825475093 |
| 2.01166284 | 0.866767264 | 0.386069542 | 0.825533647 |
| 1.983593587 | -0.866612382 | 0.386154427 | 0.825533647 |
| 2.071997723 | 0.866594702 | 0.386164118 | 0.825533647 |
| 0.119422323 | 0.866506881 | 0.386212255 | 0.825533647 |
| 0.085000941 | -0.866501778 | 0.386215052 | 0.825533647 |
| 0.212661869 | 0.866496509 | 0.38621794 | 0.825533647 |
| 1.067439714 | -0.866467803 | 0.386233675 | 0.825533647 |
| 0.37439537 | 0.866432763 | 0.386252884 | 0.825533647 |
| 1.014851059 | -0.866357455 | 0.386294167 | 0.825533647 |
| 0.183669911 | 0.866349226 | 0.386298679 | 0.825533647 |
| 0.103889946 | -0.866336044 | 0.386305905 | 0.825533647 |
| 0.112815462 | 0.866291939 | 0.386330086 | 0.825533647 |
| 1.988400282 | 0.866177641 | 0.386392753 | 0.825533647 |
| 0.08553205 | 0.866170019 | 0.386396932 | 0.825533647 |
| 0.116423476 | 0.866166142 | 0.386399058 | 0.825533647 |
| 2.640868987 | -0.866161527 | 0.386401588 | 0.825533647 |
| 0.234830943 | 0.866159559 | 0.386402668 | 0.825533647 |
| 0.666618477 | -0.866142909 | 0.386411797 | 0.825533647 |
| 1.599037784 | -0.865959114 | 0.386512583 | 0.825678775 |
| 1.633468041 | -0.865937619 | 0.386524372 | 0.825678775 |

| | | | |
|---|---|---|---|
| 0.624699689 | -0.865894517 | 0.38654801 | 0.825678775 |
| 0.420627645 | -0.865751242 | 0.386626593 | 0.825678775 |
| 2.079691794 | -0.865747097 | 0.386628866 | 0.825678775 |
| 0.279788878 | -0.865738405 | 0.386633634 | 0.825678775 |
| 1.715603828 | 0.865726998 | 0.386639891 | 0.825678775 |
| 1.540051562 | -0.865722805 | 0.386642191 | 0.825678775 |
| 0.092762109 | 0.86559889 | 0.386710165 | 0.82570294 |
| 0.192793076 | 0.865507276 | 0.386760424 | 0.82570294 |
| 0.115459311 | 0.865492595 | 0.386768479 | 0.82570294 |
| 0.174095468 | 0.865464508 | 0.386783888 | 0.82570294 |
| 2.55774919 | 0.865413834 | 0.386811691 | 0.82570294 |
| 0.309744514 | -0.865399149 | 0.386819748 | 0.82570294 |
| 3.243651516 | -0.865378384 | 0.386831141 | 0.82570294 |
| 0.159662136 | 0.865375937 | 0.386832484 | 0.82570294 |
| 0.148593276 | -0.865369013 | 0.386836283 | 0.82570294 |
| 0.251145479 | -0.865321772 | 0.386862204 | 0.825714919 |
| 1.026705962 | 0.865263131 | 0.386894382 | 0.825740251 |
| 0.568647384 | 0.86519969 | 0.386929196 | 0.825771205 |
| 3.233572843 | 0.865096945 | 0.386985582 | 0.825790239 |
| 0.482892301 | -0.865079469 | 0.386995173 | 0.825790239 |
| 0.283740529 | -0.865016863 | 0.387029533 | 0.825790239 |
| 0.084406024 | -0.86501094 | 0.387032784 | 0.825790239 |
| 1.180634037 | 0.864998399 | 0.387039667 | 0.825790239 |
| 0.203190235 | 0.864840969 | 0.387126081 | 0.825911568 |
| 1.137778103 | 0.864820787 | 0.38713716 | 0.825911568 |
| 3.252127474 | 0.864674946 | 0.387217224 | 0.825995823 |
| 0.396878553 | 0.864651443 | 0.387230128 | 0.825995823 |
| 0.50731026 | -0.864637832 | 0.387237601 | 0.825995823 |
| 0.398874508 | -0.864592991 | 0.387262221 | 0.826002832 |
| 0.674282786 | -0.864543059 | 0.387289637 | 0.826002832 |
| 2.560391115 | 0.864520845 | 0.387301834 | 0.826002832 |
| 0.581871482 | -0.864448004 | 0.387341832 | 0.826044805 |
| 0.229237554 | 0.864351396 | 0.387394884 | 0.826058486 |
| 1.093389765 | -0.864334988 | 0.387403895 | 0.826058486 |
| 0.485284693 | 0.86432533 | 0.387409199 | 0.826058486 |
| 1.563328043 | 0.864269606 | 0.387439802 | 0.826080418 |
| 0.279705459 | -0.864197752 | 0.387479267 | 0.826121239 |
| 0.79442086 | 0.864062879 | 0.38755335 | 0.826186285 |
| 3.238628969 | -0.864061405 | 0.387554159 | 0.826186285 |
| 0.162898169 | -0.86401413 | 0.387580128 | 0.826186285 |
| 0.735931799 | 0.863994236 | 0.387591057 | 0.826186285 |
| 0.160402784 | -0.863939017 | 0.387621392 | 0.826207631 |
| 1.53016729 | -0.863857455 | 0.387666201 | 0.826230517 |
| 0.698358392 | -0.863845495 | 0.387672772 | 0.826230517 |
| 0.257433503 | -0.863713882 | 0.387745086 | 0.826312878 |

| | | | |
|---|---|---|---|
| 0.573139113 | 0.863622513 | 0.387795293 | 0.826312878 |
| 2.571315633 | 0.863620703 | 0.387796287 | 0.826312878 |
| 0.117733477 | 0.863591953 | 0.387812086 | 0.826312878 |
| 0.63961158 | 0.863505607 | 0.387859538 | 0.826312878 |
| 2.627607124 | -0.863481118 | 0.387872997 | 0.826312878 |
| 0.351787142 | -0.863452059 | 0.387888967 | 0.826312878 |
| 1.083032356 | 0.863433979 | 0.387898904 | 0.826312878 |
| 2.677476718 | 0.863431358 | 0.387900345 | 0.826312878 |
| 0.322007504 | -0.863395154 | 0.387920243 | 0.826312878 |
| 0.113587557 | -0.863324177 | 0.387959255 | 0.826312878 |
| 0.289762196 | 0.863294065 | 0.387975807 | 0.826312878 |
| 0.20170221 | 0.863280619 | 0.387983197 | 0.826312878 |
| 0.351444765 | 0.863237576 | 0.388006858 | 0.826312878 |
| 1.537538437 | 0.863220456 | 0.388016269 | 0.826312878 |
| 0.298956036 | -0.863036176 | 0.388117577 | 0.826401285 |
| 0.478671517 | -0.863002547 | 0.388136066 | 0.826401285 |
| 1.057437605 | 0.863002267 | 0.38813622 | 0.826401285 |
| 0.603465383 | 0.862997056 | 0.388139086 | 0.826401285 |
| 0.234478734 | 0.862842547 | 0.388224042 | 0.826538887 |
| 0.116502399 | 0.862617772 | 0.388347656 | 0.826758771 |
| 1.987247081 | 0.862577284 | 0.388369925 | 0.826762888 |
| 0.223426261 | -0.862494831 | 0.388415276 | 0.826771404 |
| 0.72929581 | 0.862450668 | 0.388439569 | 0.826771404 |
| 2.062330282 | -0.862407814 | 0.388463142 | 0.826771404 |
| 0.37689028 | 0.862391428 | 0.388472156 | 0.826771404 |
| 0.160327637 | -0.862358005 | 0.388490542 | 0.826771404 |
| 0.366189492 | -0.862320363 | 0.38851125 | 0.826771404 |
| 0.412155869 | -0.862296875 | 0.388524172 | 0.826771404 |
| 0.475506489 | -0.862219468 | 0.388566758 | 0.826771404 |
| 2.57805454 | 0.862206471 | 0.388573909 | 0.826771404 |
| 0.847772742 | -0.862194744 | 0.388580362 | 0.826771404 |
| 1.097821174 | -0.862144533 | 0.388607988 | 0.826771404 |
| 0.481461341 | -0.862126441 | 0.388617943 | 0.826771404 |
| 2.082585143 | -0.862072876 | 0.388647416 | 0.826790846 |
| 0.716470596 | -0.862026344 | 0.388673021 | 0.826802056 |
| 0.408554201 | 0.861933184 | 0.388724287 | 0.826853937 |
| 2.066741989 | 0.861908114 | 0.388738084 | 0.826853937 |
| 0.456317387 | -0.861863439 | 0.38876267 | 0.826862976 |
| 0.257268076 | -0.86178086 | 0.38880812 | 0.826875495 |
| 0.786149585 | -0.861778841 | 0.388809231 | 0.826875495 |
| 0.147877644 | -0.861643959 | 0.388883473 | 0.826962988 |
| 0.227990464 | -0.861605494 | 0.388904647 | 0.826962988 |
| 0.398150948 | 0.861580703 | 0.388918294 | 0.826962988 |
| 0.200855293 | 0.861531486 | 0.388945387 | 0.826962988 |
| 2.110080081 | -0.861482417 | 0.388972401 | 0.826962988 |

| | | | |
|---|---|---|---|
| 0.243342511 | -0.861482404 | 0.388972409 | 0.826962988 |
| 1.978917304 | 0.861388983 | 0.389023842 | 0.827005155 |
| 0.558993082 | -0.861372488 | 0.389032923 | 0.827005155 |
| 3.235548054 | 0.861322273 | 0.389060572 | 0.82702069 |
| 0.202945019 | -0.861244293 | 0.38910351 | 0.827068721 |
| 0.113544824 | 0.861157281 | 0.389151425 | 0.827127326 |
| 0.312380769 | 0.861011748 | 0.389231573 | 0.827254433 |
| 0.392695237 | 0.860818415 | 0.389338061 | 0.827297133 |
| 0.22670859 | 0.86075805 | 0.389371314 | 0.827297133 |
| 2.581907678 | -0.860729898 | 0.389386822 | 0.827297133 |
| 0.134374305 | 0.86070543 | 0.389400301 | 0.827297133 |
| 0.413648199 | -0.860697806 | 0.389404502 | 0.827297133 |
| 0.483762099 | 0.860683492 | 0.389412388 | 0.827297133 |
| 0.477898601 | 0.860681594 | 0.389413433 | 0.827297133 |
| 1.370282301 | 0.86062827 | 0.389442811 | 0.827297133 |
| 0.789325868 | -0.860621755 | 0.3894464 | 0.827297133 |
| 0.354268907 | -0.860605889 | 0.389455141 | 0.827297133 |
| 1.534690262 | -0.860505369 | 0.389510525 | 0.827322612 |
| 0.44492556 | -0.860478934 | 0.389525091 | 0.827322612 |
| 1.988607959 | -0.860393386 | 0.38957223 | 0.827322612 |
| 0.306349975 | 0.860368978 | 0.389585681 | 0.827322612 |
| 0.153398114 | 0.860351545 | 0.389595288 | 0.827322612 |
| 0.735317187 | -0.860332985 | 0.389605516 | 0.827322612 |
| 0.67528678 | -0.860325621 | 0.389609574 | 0.827322612 |
| 0.278890037 | 0.860250705 | 0.38965086 | 0.827336456 |
| 0.619961667 | -0.86011016 | 0.389728321 | 0.827336456 |
| 0.559458992 | 0.860103382 | 0.389732057 | 0.827336456 |
| 0.191252186 | -0.86010099 | 0.389733375 | 0.827336456 |
| 0.38627132 | -0.860051833 | 0.389760471 | 0.827336456 |
| 1.170830445 | 0.859993046 | 0.389792876 | 0.827336456 |
| 0.384159028 | -0.859978415 | 0.389800941 | 0.827336456 |
| 2.032101431 | -0.85997242 | 0.389804246 | 0.827336456 |
| 0.356344591 | -0.859966073 | 0.389807745 | 0.827336456 |
| 0.360589024 | -0.859919972 | 0.389833159 | 0.827336456 |
| 0.804086784 | 0.85990482 | 0.389841511 | 0.827336456 |
| 0.467001294 | 0.859839616 | 0.389877458 | 0.827336456 |
| 0.551349876 | -0.85983387 | 0.389880626 | 0.827336456 |
| 0.346609612 | -0.859685878 | 0.389962221 | 0.827466416 |
| 0.469793915 | 0.859561913 | 0.390030577 | 0.827568271 |
| 0.353018236 | -0.859443244 | 0.39009602 | 0.827663935 |
| 0.229231216 | 0.859404446 | 0.390117418 | 0.827666143 |
| 0.338500566 | 0.859310358 | 0.390169311 | 0.827683746 |
| 0.277613789 | 0.859309269 | 0.390169912 | 0.827683746 |
| 0.445178507 | -0.859278675 | 0.390186786 | 0.827683746 |
| 0.576865097 | 0.859222495 | 0.390217775 | 0.827706297 |

| | | | |
|---|---|---|---|
| 0.102256013 | 0.859165206 | 0.390249377 | 0.827730145 |
| 0.497237343 | -0.859125487 | 0.390271287 | 0.827733437 |
| 3.243005506 | 0.859070851 | 0.390301428 | 0.827754184 |
| 0.446666537 | -0.85895923 | 0.39036301 | 0.827841605 |
| 0.176081015 | -0.858855659 | 0.390420155 | 0.82791961 |
| 1.680247538 | 0.858734544 | 0.390486988 | 0.828018147 |
| 0.532798141 | -0.858588288 | 0.390567702 | 0.828105578 |
| 0.462019653 | 0.858586018 | 0.390568955 | 0.828105578 |
| 1.68406858 | -0.858529313 | 0.390600251 | 0.828106953 |
| 1.161722509 | 0.858511038 | 0.390610338 | 0.828106953 |
| 0.16636273 | -0.85838037 | 0.390682463 | 0.828180701 |
| 0.524015412 | 0.85837421 | 0.390685863 | 0.828180701 |
| 3.232261419 | 0.85830655 | 0.390723214 | 0.828216695 |
| 3.239283086 | -0.858177607 | 0.390794399 | 0.828324402 |
| 2.016525354 | -0.85809212 | 0.390841598 | 0.828381259 |
| 1.038509485 | -0.858014068 | 0.390884695 | 0.828429417 |
| 1.199746629 | 0.857950853 | 0.390919602 | 0.828460213 |
| 2.564952972 | 0.857863562 | 0.390967807 | 0.828501955 |
| 1.218008124 | -0.857758432 | 0.391025867 | 0.828501955 |
| 3.247969795 | -0.857753935 | 0.391028351 | 0.828501955 |
| 1.504147316 | -0.857744464 | 0.391033582 | 0.828501955 |
| 1.112361349 | 0.857714721 | 0.391050009 | 0.828501955 |
| 1.052638459 | 0.857606516 | 0.391109776 | 0.828501955 |
| 3.23684684 | -0.857601547 | 0.391112521 | 0.828501955 |
| 0.380956489 | 0.857566446 | 0.39113191 | 0.828501955 |
| 0.182866818 | -0.857503718 | 0.391166561 | 0.828501955 |
| 0.092373026 | -0.857501732 | 0.391167658 | 0.828501955 |
| 2.601655235 | -0.857468485 | 0.391186025 | 0.828501955 |
| 1.568220369 | 0.85743964 | 0.39120196 | 0.828501955 |
| 0.182074144 | 0.85743477 | 0.39120465 | 0.828501955 |
| 1.015689373 | -0.857398693 | 0.391224581 | 0.828501955 |
| 0.212664344 | -0.857248375 | 0.391307633 | 0.828634673 |
| 1.982963168 | 0.857132909 | 0.391371436 | 0.828713395 |
| 0.129839227 | 0.857107326 | 0.391385573 | 0.828713395 |
| 0.141066376 | -0.856847135 | 0.391529372 | 0.828974702 |
| 0.11875382 | 0.856748589 | 0.391583844 | 0.829046862 |
| 1.609027847 | 0.856584703 | 0.391674443 | 0.829053405 |
| 0.349363866 | -0.856558086 | 0.391689158 | 0.829053405 |
| 0.312547073 | -0.856509188 | 0.391716193 | 0.829053405 |
| 0.68406065 | 0.856486867 | 0.391728534 | 0.829053405 |
| 3.235085471 | 0.856472943 | 0.391736233 | 0.829053405 |
| 0.465666611 | 0.856472255 | 0.391736613 | 0.829053405 |
| 1.132244998 | -0.856462059 | 0.391742251 | 0.829053405 |
| 0.461146823 | -0.856435422 | 0.391756979 | 0.829053405 |
| 0.770208808 | -0.856411054 | 0.391770453 | 0.829053405 |

| | | | |
|---|---|---|---|
| 0.325819474 | -0.856349487 | 0.391804496 | 0.829082294 |
| 0.50357026 | 0.856296119 | 0.391834008 | 0.829101592 |
| 0.283686602 | -0.856112836 | 0.391935369 | 0.829256945 |
| 0.148512384 | -0.856053751 | 0.391968049 | 0.829256945 |
| 0.542334953 | 0.856030875 | 0.391980702 | 0.829256945 |
| 0.328003899 | -0.856015852 | 0.391989011 | 0.829256945 |
| 0.741778575 | -0.855843976 | 0.392084087 | 0.82940646 |
| 0.183361962 | -0.855814332 | 0.392100486 | 0.82940646 |
| 1.528845374 | -0.855759201 | 0.392130986 | 0.829415198 |
| 0.529341804 | 0.855733119 | 0.392145417 | 0.829415198 |
| 2.572394084 | -0.855679507 | 0.392175079 | 0.829434787 |
| 0.765037211 | -0.855640879 | 0.392196451 | 0.829436843 |
| 0.138527331 | -0.855492819 | 0.392278378 | 0.829489679 |
| 1.149453377 | 0.855487261 | 0.392281454 | 0.829489679 |
| 0.229885126 | -0.855472172 | 0.392289804 | 0.829489679 |
| 0.128633596 | 0.855448252 | 0.392303041 | 0.829489679 |
| 0.598827473 | 0.85535662 | 0.392353751 | 0.82955376 |
| 0.141673461 | -0.855305535 | 0.392382024 | 0.829570399 |
| 0.533944267 | 0.855117841 | 0.392485913 | 0.82971322 |
| 0.35784689 | -0.85510079 | 0.392495352 | 0.82971322 |
| 0.47462928 | 0.855070867 | 0.392511917 | 0.82971322 |
| 0.341978146 | 0.855029751 | 0.392534678 | 0.82971322 |
| 0.207459619 | -0.854999159 | 0.392551613 | 0.82971322 |
| 1.604480418 | -0.854818039 | 0.39265189 | 0.829874109 |
| 0.524991645 | 0.854766288 | 0.392680545 | 0.829874109 |
| 0.393931793 | 0.854751079 | 0.392688966 | 0.829874109 |
| 1.185776062 | 0.854656449 | 0.392741367 | 0.829899307 |
| 0.499057974 | -0.854655825 | 0.392741713 | 0.829899307 |
| 0.636566808 | -0.854567413 | 0.392790674 | 0.829936382 |
| 0.436364258 | -0.854550423 | 0.392800084 | 0.829936382 |
| 1.31404822 | -0.854494178 | 0.392831234 | 0.829959068 |
| 0.490709677 | -0.854409819 | 0.392877958 | 0.830014653 |
| 1.590759438 | -0.854324548 | 0.392925189 | 0.830040694 |
| 0.989396051 | 0.854313852 | 0.392931114 | 0.830040694 |
| 0.653344877 | 0.85426077 | 0.392960519 | 0.830059682 |
| 0.714041375 | -0.85413711 | 0.393029024 | 0.830110336 |
| 1.211335369 | 0.854065275 | 0.393068823 | 0.830110336 |
| 0.290065248 | -0.854045958 | 0.393079526 | 0.830110336 |
| 0.1626082 | 0.854045659 | 0.393079691 | 0.830110336 |
| 0.454440047 | 0.85403322 | 0.393086583 | 0.830110336 |
| 1.600903693 | 0.853984592 | 0.393113527 | 0.830124118 |
| 0.110594282 | 0.853846276 | 0.39319017 | 0.830242843 |
| 0.509360415 | -0.85360787 | 0.393322297 | 0.830435136 |
| 0.6944317 | -0.853607033 | 0.39332276 | 0.830435136 |
| 0.260318156 | -0.85351808 | 0.393372065 | 0.830435136 |

| | | | |
|---|---|---|---|
| 0.665482644 | -0.853440686 | 0.393414967 | 0.830435136 |
| 0.120558047 | -0.853427324 | 0.393422374 | 0.830435136 |
| 1.043917417 | -0.85342302 | 0.39342476 | 0.830435136 |
| 0.40966938 | 0.853413446 | 0.393430068 | 0.830435136 |
| 0.096389141 | 0.853387165 | 0.393444637 | 0.830435136 |
| 0.397645694 | 0.853150134 | 0.393576053 | 0.830669391 |
| 0.109821064 | 0.853019574 | 0.39364845 | 0.830764739 |
| 0.282085087 | -0.852993451 | 0.393662936 | 0.830764739 |
| 0.421482856 | 0.852958122 | 0.393682528 | 0.830764739 |
| 2.645304582 | 0.852590682 | 0.393886332 | 0.831151675 |
| 1.986183307 | -0.852513496 | 0.393929152 | 0.831194814 |
| 0.438965417 | -0.85248013 | 0.393947663 | 0.831194814 |
| 0.140084254 | 0.852418572 | 0.393981816 | 0.831205505 |
| 0.792821412 | 0.852397302 | 0.393993617 | 0.831205505 |
| 0.319611364 | -0.852264144 | 0.394067502 | 0.831318244 |
| 0.648500512 | 0.852172628 | 0.394118286 | 0.83138224 |
| 0.217891461 | -0.852114106 | 0.394150763 | 0.831407613 |
| 0.635585606 | 0.85184435 | 0.394300487 | 0.831659029 |
| 0.633336499 | 0.851825657 | 0.394310864 | 0.831659029 |
| 0.43181916 | -0.85178598 | 0.394332889 | 0.831662341 |
| 2.624844138 | -0.851601825 | 0.394435126 | 0.83176185 |
| 0.19261734 | -0.851563236 | 0.394456552 | 0.83176185 |
| 0.313061294 | 0.851443208 | 0.394523198 | 0.83176185 |
| 0.554971106 | -0.851412803 | 0.394540082 | 0.83176185 |
| 0.788946756 | 0.851403346 | 0.394545334 | 0.83176185 |
| 1.58804689 | -0.851333155 | 0.394584312 | 0.83176185 |
| 0.302212164 | -0.851300694 | 0.394602339 | 0.83176185 |
| 1.086313925 | -0.85129569 | 0.394605119 | 0.83176185 |
| 1.690739951 | 0.851242739 | 0.394634526 | 0.83176185 |
| 0.22578082 | -0.851189665 | 0.394664003 | 0.83176185 |
| 1.134381425 | 0.851164165 | 0.394678166 | 0.83176185 |
| 0.182298653 | 0.85114897 | 0.394686606 | 0.83176185 |
| 0.445351637 | 0.851108009 | 0.394709357 | 0.83176185 |
| 1.231288169 | -0.851077806 | 0.394726133 | 0.83176185 |
| 1.906216018 | -0.851039532 | 0.394747393 | 0.83176185 |
| 0.59867634 | -0.850995594 | 0.3947718 | 0.83176185 |
| 0.078720421 | 0.850991518 | 0.394774065 | 0.83176185 |
| 0.543378683 | 0.85097403 | 0.394783779 | 0.83176185 |
| 3.235747288 | 0.850967452 | 0.394787433 | 0.83176185 |
| 0.15877838 | -0.850964233 | 0.394789222 | 0.83176185 |
| 1.144183038 | -0.850788215 | 0.394887009 | 0.831924764 |
| 3.234785981 | -0.850576975 | 0.395004384 | 0.832122806 |
| 0.223225713 | -0.850514478 | 0.395039115 | 0.832122806 |
| 0.340420075 | 0.850498863 | 0.395047792 | 0.832122806 |
| 0.606515467 | -0.850462605 | 0.395067943 | 0.832122806 |

| | | | |
|---|---|---|---|
| 0.447450775 | -0.850371045 | 0.395118829 | 0.832122806 |
| 0.240744754 | -0.850362334 | 0.395123671 | 0.832122806 |
| 0.231172673 | -0.850307589 | 0.395154099 | 0.832122806 |
| 0.192086726 | 0.850295905 | 0.395160593 | 0.832122806 |
| 2.038676692 | 0.850249539 | 0.395186365 | 0.832122806 |
| 0.062847238 | 0.850232842 | 0.395195646 | 0.832122806 |
| 0.334893014 | -0.850213957 | 0.395206144 | 0.832122806 |
| 0.684172003 | -0.850056713 | 0.395293556 | 0.83217268 |
| 1.055362802 | -0.850004209 | 0.395322746 | 0.83217268 |
| 3.232804898 | 0.849978109 | 0.395337257 | 0.83217268 |
| 1.571231153 | -0.84997798 | 0.395337329 | 0.83217268 |
| 0.293224709 | -0.849951113 | 0.395352266 | 0.83217268 |
| 0.335469534 | -0.849950448 | 0.395352636 | 0.83217268 |
| 0.520362946 | 0.849884509 | 0.395389299 | 0.832173479 |
| 0.516916257 | -0.849876142 | 0.395393951 | 0.832173479 |
| 0.193463327 | 0.849803224 | 0.395434497 | 0.832215734 |
| 0.732532826 | 0.849688568 | 0.395498256 | 0.832225907 |
| 0.10555715 | 0.849671573 | 0.395507707 | 0.832225907 |
| 0.312211332 | 0.849631734 | 0.395529863 | 0.832225907 |
| 0.190508632 | 0.849599784 | 0.395547632 | 0.832225907 |
| 1.530328302 | -0.849556453 | 0.395571732 | 0.832225907 |
| 0.555321784 | -0.849524199 | 0.395589671 | 0.832225907 |
| 0.092885655 | 0.84944484 | 0.395633811 | 0.832225907 |
| 0.165441121 | -0.84940739 | 0.395654643 | 0.832225907 |
| 0.249918257 | -0.849386585 | 0.395666216 | 0.832225907 |
| 0.180452434 | 0.849385354 | 0.3956669 | 0.832225907 |
| 0.202820658 | 0.849365814 | 0.39567777 | 0.832225907 |
| 1.130599086 | 0.849352892 | 0.395684958 | 0.832225907 |
| 1.998596778 | -0.849184651 | 0.395778553 | 0.832329374 |
| 0.146753913 | -0.849159261 | 0.395792679 | 0.832329374 |
| 0.243647463 | -0.849154072 | 0.395795566 | 0.832329374 |
| 0.24839739 | -0.849072899 | 0.39584073 | 0.832380293 |
| 0.556789765 | 0.849014989 | 0.395872952 | 0.832380293 |
| 1.036538325 | -0.848982306 | 0.395891138 | 0.832380293 |
| 0.743481854 | 0.848963379 | 0.39590167 | 0.832380293 |
| 1.160837504 | 0.848888759 | 0.395943195 | 0.832387973 |
| 2.5360313 | -0.848883234 | 0.395946269 | 0.832387973 |
| 0.177636099 | 0.848705208 | 0.396045348 | 0.832468024 |
| 0.357819805 | -0.848654257 | 0.396073706 | 0.832468024 |
| 0.688871737 | -0.848651494 | 0.396075244 | 0.832468024 |
| 3.243173219 | -0.848631562 | 0.396086339 | 0.832468024 |
| 0.118173431 | 0.848630875 | 0.396086721 | 0.832468024 |
| 2.565148205 | 0.848503317 | 0.396157726 | 0.832574218 |
| 0.206175984 | -0.848446288 | 0.396189474 | 0.832597903 |
| 0.332048934 | -0.848373093 | 0.396230223 | 0.8326405 |

| | | | |
|---|---|---|---|
| 0.916759911 | 0.84827549 | 0.396284564 | 0.832665606 |
| 0.283344194 | -0.848252164 | 0.396297552 | 0.832665606 |
| 1.217346205 | -0.848173629 | 0.396341281 | 0.832665606 |
| 0.451767018 | -0.848152541 | 0.396353024 | 0.832665606 |
| 0.733815702 | -0.848077387 | 0.396394874 | 0.832665606 |
| 3.2298011 | -0.848042651 | 0.396414218 | 0.832665606 |
| 0.17901764 | -0.847946921 | 0.396467532 | 0.832665606 |
| 0.208824594 | 0.847941837 | 0.396470364 | 0.832665606 |
| 0.181566304 | -0.847909695 | 0.396488265 | 0.832665606 |
| 1.003721922 | 0.847878146 | 0.396505836 | 0.832665606 |
| 0.232488858 | 0.847834381 | 0.396530213 | 0.832665606 |
| 0.238723305 | 0.847825743 | 0.396535024 | 0.832665606 |
| 0.731249995 | 0.847815507 | 0.396540726 | 0.832665606 |
| 1.093124754 | 0.847782333 | 0.396559204 | 0.832665606 |
| 0.331291483 | 0.847767952 | 0.396567214 | 0.832665606 |
| 1.575189068 | 0.847763227 | 0.396569846 | 0.832665606 |
| 0.392171853 | 0.847675891 | 0.396618497 | 0.832704184 |
| 0.450667313 | -0.847656712 | 0.396629181 | 0.832704184 |
| 2.599639907 | -0.847555417 | 0.396685612 | 0.832715721 |
| 0.27550449 | 0.847532509 | 0.396698375 | 0.832715721 |
| 1.158383963 | -0.847502023 | 0.39671536 | 0.832715721 |
| 0.511116556 | 0.847499797 | 0.3967166 | 0.832715721 |
| 1.283777197 | 0.847361881 | 0.396793445 | 0.832834024 |
| 0.317825417 | 0.8472773 | 0.396840576 | 0.832889952 |
| 3.235034381 | -0.847208518 | 0.396878907 | 0.832927403 |
| 0.678709793 | 0.847109008 | 0.396934365 | 0.833000795 |
| 0.411683881 | 0.846958426 | 0.397018295 | 0.833020789 |
| 0.694118893 | 0.846919919 | 0.397039759 | 0.833020789 |
| 1.993037111 | 0.846908535 | 0.397046105 | 0.833020789 |
| 0.425061868 | 0.846899948 | 0.397050891 | 0.833020789 |
| 0.284680201 | -0.84685771 | 0.397074437 | 0.833020789 |
| 0.38921112 | -0.846849356 | 0.397079094 | 0.833020789 |
| 0.398552245 | 0.846834614 | 0.397087312 | 0.833020789 |
| 0.469793033 | 0.846782816 | 0.397116188 | 0.833038385 |
| 0.620422211 | 0.846736758 | 0.397141866 | 0.833049269 |
| 0.166344249 | -0.846522285 | 0.397261447 | 0.833225629 |
| 0.240424641 | -0.84649003 | 0.397279433 | 0.833225629 |
| 0.194668583 | -0.846475703 | 0.397287423 | 0.833225629 |
| 0.188351744 | 0.846328282 | 0.397369634 | 0.833347059 |
| 0.465392036 | -0.846298374 | 0.397386315 | 0.833347059 |
| 0.143353588 | 0.846239744 | 0.397419015 | 0.833372649 |
| 0.708441165 | 0.846144716 | 0.397472018 | 0.83343183 |
| 0.139411476 | -0.846115645 | 0.397488234 | 0.83343183 |
| 3.200602328 | -0.846067048 | 0.397515342 | 0.833445688 |
| 0.15847141 | 0.845982004 | 0.397562784 | 0.833495649 |

| | | | |
|---|---|---|---|
| 3.255444544 | -0.845806328 | 0.397660795 | 0.833495649 |
| 1.512128525 | -0.845784736 | 0.397672842 | 0.833495649 |
| 0.34422598 | -0.845769915 | 0.397681112 | 0.833495649 |
| 1.570481442 | 0.845759452 | 0.39768695 | 0.833495649 |
| 0.203737939 | 0.845754664 | 0.397689621 | 0.833495649 |
| 0.121231891 | 0.84575308 | 0.397690505 | 0.833495649 |
| 0.502027064 | 0.845687414 | 0.397727146 | 0.833495649 |
| 0.109001982 | 0.845685199 | 0.397728382 | 0.833495649 |
| 0.351263944 | -0.845617716 | 0.397766039 | 0.833495649 |
| 1.578595017 | -0.845589707 | 0.397781669 | 0.833495649 |
| 0.156852114 | -0.845538106 | 0.397810466 | 0.833495649 |
| 0.19775921 | 0.84549354 | 0.397835338 | 0.833495649 |
| 0.428715501 | 0.845453381 | 0.397857751 | 0.833495649 |
| 1.680068717 | 0.845423336 | 0.39787452 | 0.833495649 |
| 0.6376931 | -0.845423124 | 0.397874638 | 0.833495649 |
| 0.273601462 | -0.845399768 | 0.397887674 | 0.833495649 |
| 1.157830279 | 0.845320664 | 0.397931827 | 0.833525377 |
| 0.096657669 | -0.845300884 | 0.397942867 | 0.833525377 |
| 1.513259484 | 0.845122668 | 0.398042354 | 0.833588632 |
| 0.109335808 | 0.845100913 | 0.398054498 | 0.833588632 |
| 0.274479441 | 0.845068524 | 0.398072581 | 0.833588632 |
| 0.604599489 | -0.845059844 | 0.398077427 | 0.833588632 |
| 1.494693772 | 0.845037 | 0.398090181 | 0.833588632 |
| 0.653052514 | -0.845026432 | 0.398096081 | 0.833588632 |
| 0.363865073 | 0.844982996 | 0.398120333 | 0.833596482 |
| 0.20248251 | 0.844935717 | 0.398146731 | 0.833608827 |
| 0.078285965 | 0.844798433 | 0.39822339 | 0.833717492 |
| 3.23667238 | -0.844743968 | 0.398253805 | 0.833717492 |
| 2.608631802 | -0.844704639 | 0.398275769 | 0.833717492 |
| 0.2372958 | -0.844695891 | 0.398280655 | 0.833717492 |
| 0.579793548 | 0.844525235 | 0.398375968 | 0.833727832 |
| 1.977014301 | -0.844469287 | 0.398407219 | 0.833727832 |
| 0.260926771 | -0.844411779 | 0.398439342 | 0.833727832 |
| 0.092826954 | -0.84440996 | 0.398440359 | 0.833727832 |
| 0.183285227 | 0.844390361 | 0.398451307 | 0.833727832 |
| 0.555993761 | -0.844378813 | 0.398457758 | 0.833727832 |
| 0.736197076 | -0.844364649 | 0.39846567 | 0.833727832 |
| 2.049465041 | -0.844302693 | 0.398500282 | 0.833727832 |
| 0.853144121 | -0.844234877 | 0.398538169 | 0.833727832 |
| 0.246943823 | -0.844209816 | 0.39855217 | 0.833727832 |
| 0.246943823 | -0.844209816 | 0.39855217 | 0.833727832 |
| 0.246943823 | -0.844209816 | 0.39855217 | 0.833727832 |
| 0.246943823 | -0.844209816 | 0.39855217 | 0.833727832 |
| 2.011029748 | -0.844086532 | 0.398621053 | 0.83376407 |
| 0.169919399 | -0.844074938 | 0.398627532 | 0.83376407 |

| | | | |
|---|---|---|---|
| 0.172917319 | 0.844033087 | 0.398650917 | 0.83376407 |
| 0.294427939 | 0.843999061 | 0.39866993 | 0.83376407 |
| 1.091163873 | 0.843995309 | 0.398672027 | 0.83376407 |
| 0.247362843 | 0.843941169 | 0.398702281 | 0.833784454 |
| 0.208283327 | 0.843896736 | 0.398727112 | 0.833793495 |
| 0.296988434 | 0.843781802 | 0.398791346 | 0.833884929 |
| 0.271187094 | -0.843697538 | 0.398838444 | 0.833940521 |
| 3.241550186 | 0.843638144 | 0.398871643 | 0.83396705 |
| 1.135254817 | -0.843542839 | 0.398924917 | 0.834035547 |
| 0.152932058 | -0.843416142 | 0.398995747 | 0.834140739 |
| 0.351158409 | 0.843349694 | 0.399032898 | 0.834175514 |
| 0.391732069 | 0.843248103 | 0.399089701 | 0.834251365 |
| 0.396733048 | -0.843164662 | 0.399136359 | 0.834306004 |
| 1.090691871 | 0.84308989 | 0.399178173 | 0.834350511 |
| 3.243980027 | 0.842980807 | 0.399239178 | 0.83436589 |
| 0.450704959 | -0.842921764 | 0.399272201 | 0.83436589 |
| 0.391184094 | -0.842904418 | 0.399281902 | 0.83436589 |
| 0.570135664 | 0.842828935 | 0.399324123 | 0.83436589 |
| 0.072365244 | 0.842813437 | 0.399332792 | 0.83436589 |
| 0.151143812 | -0.842782469 | 0.399350115 | 0.83436589 |
| 0.554792704 | 0.842754104 | 0.399365981 | 0.83436589 |
| 1.560333844 | -0.842750124 | 0.399368208 | 0.83436589 |
| 2.626327403 | 0.842726711 | 0.399381305 | 0.83436589 |
| 0.298630808 | -0.842667484 | 0.399414437 | 0.83436589 |
| 0.128610145 | 0.842642753 | 0.399428273 | 0.83436589 |
| 0.35455901 | -0.842627749 | 0.399436667 | 0.83436589 |
| 0.106261787 | 0.842599786 | 0.399452311 | 0.83436589 |
| 0.536307403 | -0.842407398 | 0.399559954 | 0.834547857 |
| 1.204033998 | -0.842360699 | 0.399586085 | 0.834559564 |
| 0.128440906 | -0.842318524 | 0.399609685 | 0.834565983 |
| 0.113466656 | -0.841960037 | 0.399810323 | 0.834942119 |
| 2.081737159 | -0.841814848 | 0.399891599 | 0.83506896 |
| 2.570326046 | -0.841740597 | 0.399933169 | 0.835112874 |
| 3.229152763 | 0.841542129 | 0.400044294 | 0.835302019 |
| 0.117368722 | -0.841330647 | 0.400162726 | 0.8355064 |
| 2.096637622 | -0.841221668 | 0.400223764 | 0.835590931 |
| 0.590970461 | 0.841182693 | 0.400245595 | 0.835593601 |
| 0.26485262 | -0.841087552 | 0.400298888 | 0.835649355 |
| 0.254197051 | -0.841061634 | 0.400313407 | 0.835649355 |
| 0.072345879 | 0.841008483 | 0.400343182 | 0.835668605 |
| 0.132431397 | -0.840860123 | 0.4004263 | 0.835798644 |
| 0.165662123 | 0.840823905 | 0.400446593 | 0.835798644 |
| 0.466341782 | 0.840676823 | 0.400529008 | 0.835887873 |
| 0.276252599 | -0.840674228 | 0.400530462 | 0.835887873 |
| 1.597446312 | 0.840569238 | 0.400589298 | 0.835967751 |

| | | | |
|---|---|---|---|
| 0.981919395 | -0.84043162 | 0.400666426 | 0.836085791 |
| 0.182539012 | -0.840215852 | 0.400787372 | 0.836286665 |
| 0.088406238 | -0.840186501 | 0.400803826 | 0.836286665 |
| 0.153644569 | 0.840144931 | 0.400827131 | 0.836292373 |
| 0.465097173 | -0.840073746 | 0.400867039 | 0.836307628 |
| 0.399792802 | 0.840058511 | 0.400875581 | 0.836307628 |
| 0.748270951 | -0.839947977 | 0.400937556 | 0.83636118 |
| 0.47293078 | -0.839898493 | 0.400965303 | 0.83636118 |
| 0.833975821 | -0.839858622 | 0.40098766 | 0.83636118 |
| 0.311060341 | 0.83983625 | 0.401000205 | 0.83636118 |
| 0.428148782 | -0.839786667 | 0.40102801 | 0.83636118 |
| 0.437146576 | 0.839764788 | 0.40104028 | 0.83636118 |
| 1.573173744 | -0.839755934 | 0.401045245 | 0.83636118 |
| 1.147837985 | -0.839600752 | 0.401132277 | 0.83640192 |
| 0.479627864 | -0.839597076 | 0.401134339 | 0.83640192 |
| 0.611777921 | 0.8395778 | 0.401145151 | 0.83640192 |
| 0.194216236 | -0.839574384 | 0.401147067 | 0.83640192 |
| 0.151879143 | 0.839455392 | 0.401213811 | 0.83644214 |
| 3.242166332 | 0.83943703 | 0.401224112 | 0.83644214 |
| 0.140961901 | 0.839429965 | 0.401228075 | 0.83644214 |
| 0.138787581 | -0.839340163 | 0.401278451 | 0.836494933 |
| 1.088868386 | -0.839311473 | 0.401294546 | 0.836494933 |
| 0.115242288 | 0.839226818 | 0.401342041 | 0.836551045 |
| 0.253767779 | -0.839138335 | 0.401391686 | 0.836569286 |
| 0.781636723 | -0.839100737 | 0.401412783 | 0.836569286 |
| 0.199134328 | -0.839096451 | 0.401415188 | 0.836569286 |
| 0.251110267 | -0.839046858 | 0.401443016 | 0.836569286 |
| 0.46927455 | 0.839001608 | 0.401468407 | 0.836569286 |
| 0.430160609 | 0.838991202 | 0.401474247 | 0.836569286 |
| 0.459583275 | 0.838922827 | 0.401512617 | 0.836572516 |
| 0.15671193 | -0.83891511 | 0.401516948 | 0.836572516 |
| 0.146620089 | 0.838660108 | 0.40166007 | 0.836622051 |
| 0.16713696 | 0.838644161 | 0.401669022 | 0.836622051 |
| 3.232294993 | -0.838631442 | 0.401676161 | 0.836622051 |
| 2.016845442 | 0.838594973 | 0.401696633 | 0.836622051 |
| 0.118537497 | -0.838577177 | 0.401706623 | 0.836622051 |
| 1.848545082 | -0.838558559 | 0.401717074 | 0.836622051 |
| 0.666089195 | -0.838552829 | 0.401720291 | 0.836622051 |
| 3.235547276 | 0.838542347 | 0.401726175 | 0.836622051 |
| 0.604468728 | 0.838498825 | 0.401750607 | 0.836622051 |
| 0.393679883 | -0.838497643 | 0.401751271 | 0.836622051 |
| 0.152399421 | -0.8384695 | 0.40176707 | 0.836622051 |
| 0.196154251 | 0.838415373 | 0.401797458 | 0.836637073 |
| 0.059946953 | -0.838186386 | 0.401926032 | 0.836637073 |
| 0.129195841 | 0.838175923 | 0.401931907 | 0.836637073 |

| | | | |
|---|---|---|---|
| 0.391416458 | -0.838142729 | 0.401950547 | 0.836637073 |
| 3.233717342 | -0.838098366 | 0.401975461 | 0.836637073 |
| 0.275072666 | -0.838082725 | 0.401984244 | 0.836637073 |
| 3.236088879 | -0.838075135 | 0.401988507 | 0.836637073 |
| 0.246577293 | -0.838055397 | 0.401999591 | 0.836637073 |
| 0.25607546 | 0.838042857 | 0.402006634 | 0.836637073 |
| 2.55493939 | 0.838016664 | 0.402021345 | 0.836637073 |
| 2.57353333 | 0.837985102 | 0.40203907 | 0.836637073 |
| 3.236745993 | 0.837910937 | 0.402080726 | 0.836637073 |
| 0.369302344 | 0.837906943 | 0.402082969 | 0.836637073 |
| 2.020866874 | -0.837862687 | 0.402107827 | 0.836637073 |
| 0.509014526 | -0.837819721 | 0.402131961 | 0.836637073 |
| 1.050584252 | -0.837782497 | 0.402152871 | 0.836637073 |
| 0.193934731 | -0.837771469 | 0.402159066 | 0.836637073 |
| 0.253764413 | 0.837718352 | 0.402188904 | 0.836637073 |
| 1.46933468 | -0.83771798 | 0.402189113 | 0.836637073 |
| 0.30999289 | -0.837657578 | 0.402223045 | 0.836637073 |
| 1.124105429 | 0.837651067 | 0.402226703 | 0.836637073 |
| 0.275210271 | 0.837650561 | 0.402226987 | 0.836637073 |
| 1.28218505 | -0.837574698 | 0.402269608 | 0.83668292 |
| 0.752536116 | 0.837520959 | 0.402299801 | 0.836702916 |
| 0.107767335 | 0.837483545 | 0.402320822 | 0.836703836 |
| 0.424136514 | 0.837309599 | 0.402418565 | 0.83684457 |
| 1.004693932 | -0.837262332 | 0.402445127 | 0.83684457 |
| 3.236896436 | -0.83721782 | 0.402470143 | 0.83684457 |
| 0.180075489 | 0.83717473 | 0.40249436 | 0.83684457 |
| 0.585886093 | -0.837164827 | 0.402499925 | 0.83684457 |
| 0.489351128 | -0.837143364 | 0.402511988 | 0.83684457 |
| 0.614905897 | -0.837079204 | 0.402548049 | 0.836876749 |
| 0.293349341 | -0.836907816 | 0.402644387 | 0.837015387 |
| 0.086089938 | 0.836887319 | 0.402655909 | 0.837015387 |
| 3.252612664 | -0.836812049 | 0.402698223 | 0.83706055 |
| 0.124266918 | -0.836690715 | 0.402766439 | 0.837159546 |
| 0.117503371 | 0.836592066 | 0.402821907 | 0.837216935 |
| 0.16535744 | 0.836545033 | 0.402848354 | 0.837216935 |
| 0.472198195 | -0.836531747 | 0.402855825 | 0.837216935 |
| 0.420076008 | -0.836291784 | 0.402990774 | 0.837434305 |
| 0.246807357 | -0.836272511 | 0.403001614 | 0.837434305 |
| 0.251362856 | 0.83599314 | 0.403158762 | 0.837585422 |
| 0.868985915 | 0.835978711 | 0.40316688 | 0.837585422 |
| 0.414510898 | -0.835978511 | 0.403166992 | 0.837585422 |
| 2.138306398 | -0.835797451 | 0.403268861 | 0.837585422 |
| 3.229173148 | 0.835755773 | 0.403292312 | 0.837585422 |
| 0.407486958 | -0.835737402 | 0.403302649 | 0.837585422 |
| 0.614348246 | -0.835715758 | 0.403314828 | 0.837585422 |

| | | | |
| --- | --- | --- | --- |
| 3.237069673 | 0.835630922 | 0.403362568 | 0.837585422 |
| 0.08249715 | -0.835612587 | 0.403372885 | 0.837585422 |
| 0.429448215 | 0.83556818 | 0.403397876 | 0.837585422 |
| 0.143382213 | -0.835540077 | 0.403413692 | 0.837585422 |
| 0.45097551 | -0.835456114 | 0.403460947 | 0.837585422 |
| 3.236704003 | -0.835442466 | 0.403468628 | 0.837585422 |
| 3.236704003 | -0.835442466 | 0.403468628 | 0.837585422 |
| 0.229399649 | -0.835420293 | 0.403481108 | 0.837585422 |
| 0.683684104 | 0.835346746 | 0.403522504 | 0.837585422 |
| 1.461798147 | 0.83527772 | 0.403561359 | 0.837585422 |
| 0.410224891 | 0.835243604 | 0.403580563 | 0.837585422 |
| 0.077880159 | 0.835243068 | 0.403580865 | 0.837585422 |
| 0.167452638 | 0.83523837 | 0.40358351 | 0.837585422 |
| 0.125249426 | -0.835185355 | 0.403613354 | 0.837585422 |
| 0.151605222 | 0.835184831 | 0.403613649 | 0.837585422 |
| 0.125866721 | 0.835172967 | 0.403620328 | 0.837585422 |
| 0.23352388 | -0.835169256 | 0.403622417 | 0.837585422 |
| 0.486849257 | 0.835165382 | 0.403624598 | 0.837585422 |
| 1.580545321 | -0.83516122 | 0.403626941 | 0.837585422 |
| 0.201635603 | 0.835154561 | 0.40363069 | 0.837585422 |
| 0.374447421 | -0.835112032 | 0.403654633 | 0.837585422 |
| 0.219254414 | 0.835068396 | 0.4036792 | 0.837585422 |
| 0.569462927 | -0.835045024 | 0.403692359 | 0.837585422 |
| 0.166442928 | -0.834926389 | 0.403759156 | 0.837681265 |
| 0.597686005 | 0.834889109 | 0.403780147 | 0.837682071 |
| 1.522722463 | -0.834833512 | 0.403811454 | 0.837700511 |
| 2.050201108 | 0.834776862 | 0.403843356 | 0.837700511 |
| 0.109674618 | -0.834763561 | 0.403850846 | 0.837700511 |
| 0.633659714 | 0.834712577 | 0.403879559 | 0.837716011 |
| 2.566205471 | -0.834665631 | 0.403905998 | 0.837716011 |
| 2.559501626 | -0.834640537 | 0.403920131 | 0.837716011 |
| 1.15437386 | 0.834507737 | 0.403994929 | 0.837794633 |
| 1.599997678 | -0.834500063 | 0.403999252 | 0.837794633 |
| 1.492647717 | 0.834297906 | 0.404113131 | 0.83798805 |
| 0.621114026 | 0.834229442 | 0.404151703 | 0.838025293 |
| 0.112179317 | 0.834140888 | 0.404201597 | 0.838054047 |
| 0.429780506 | -0.834105604 | 0.404221478 | 0.838054047 |
| 0.348147514 | 0.83409508 | 0.404227407 | 0.838054047 |
| 0.369321286 | -0.834020129 | 0.404269641 | 0.838098871 |
| 2.575713315 | -0.833944368 | 0.404312334 | 0.838144642 |
| 1.202506802 | -0.83390056 | 0.404337022 | 0.838153086 |
| 0.140430115 | -0.833745224 | 0.404424568 | 0.838249908 |
| 1.478477819 | -0.833729675 | 0.404433332 | 0.838249908 |
| 1.076989141 | -0.833707942 | 0.404445581 | 0.838249908 |
| 0.274417448 | 0.833613184 | 0.404498994 | 0.838317876 |

| | | | |
|---|---|---|---|
| 0.177563709 | -0.833333504 | 0.404656666 | 0.838601902 |
| 0.234687484 | 0.833272614 | 0.404690998 | 0.838616372 |
| 2.598889748 | -0.833222089 | 0.404719487 | 0.838616372 |
| 1.570190206 | -0.833211378 | 0.404725527 | 0.838616372 |
| 0.216045607 | -0.833165236 | 0.404751546 | 0.838627546 |
| 0.10423017 | -0.832954576 | 0.404870348 | 0.838663162 |
| 0.174963382 | -0.832935736 | 0.404880974 | 0.838663162 |
| 1.587677486 | 0.832905215 | 0.404898188 | 0.838663162 |
| 1.520719211 | -0.832852813 | 0.404927745 | 0.838663162 |
| 0.11642508 | 0.83283044 | 0.404940365 | 0.838663162 |
| 0.251220378 | -0.832809295 | 0.404952292 | 0.838663162 |
| 0.618226265 | -0.832805207 | 0.404954598 | 0.838663162 |
| 1.476535705 | 0.832787833 | 0.404964398 | 0.838663162 |
| 0.435437621 | -0.832774902 | 0.404971692 | 0.838663162 |
| 0.11252888 | -0.832769024 | 0.404975008 | 0.838663162 |
| 0.244216494 | 0.832684795 | 0.405022522 | 0.838664114 |
| 0.992760516 | -0.832668803 | 0.405031544 | 0.838664114 |
| 1.4432874 | -0.832642185 | 0.40504656 | 0.838664114 |
| 0.25548086 | -0.832619261 | 0.405059493 | 0.838664114 |
| 1.525092628 | -0.832575571 | 0.405084141 | 0.838664114 |
| 1.127162115 | -0.832534357 | 0.405107394 | 0.838664114 |
| 0.278620024 | 0.832512265 | 0.405119858 | 0.838664114 |
| 0.401133949 | -0.832421711 | 0.405170951 | 0.83872718 |
| 0.501930908 | -0.832284213 | 0.40524854 | 0.838782733 |
| 0.198508022 | 0.832252431 | 0.405266475 | 0.838782733 |
| 3.246157551 | 0.832232319 | 0.405277824 | 0.838782733 |
| 1.02425832 | -0.832227359 | 0.405280624 | 0.838782733 |
| 0.333446078 | 0.832189919 | 0.405301753 | 0.838782733 |
| 0.217880271 | -0.832154808 | 0.405321569 | 0.838782733 |
| 3.234779655 | -0.832017058 | 0.405399316 | 0.838900926 |
| 0.416208882 | 0.831950331 | 0.405436981 | 0.838936168 |
| 0.720373089 | -0.831840569 | 0.405498941 | 0.839021677 |
| 0.658718446 | -0.831657585 | 0.405602248 | 0.839172546 |
| 0.699192769 | -0.831638302 | 0.405613136 | 0.839172546 |
| 0.573172245 | -0.831546334 | 0.405665065 | 0.839237277 |
| 0.498749999 | -0.831503076 | 0.405689491 | 0.839245107 |
| 0.545916308 | -0.831426043 | 0.405732992 | 0.839263581 |
| 0.163274181 | 0.83138086 | 0.405758508 | 0.839263581 |
| 1.590372136 | 0.831377603 | 0.405760347 | 0.839263581 |
| 0.255067675 | 0.831205141 | 0.405857751 | 0.839411792 |
| 0.28577426 | 0.831133995 | 0.405897937 | 0.839411792 |
| 2.068229568 | 0.831122852 | 0.405904231 | 0.839411792 |
| 0.135941073 | -0.831042097 | 0.405949849 | 0.839411792 |
| 0.199250168 | -0.831032049 | 0.405955525 | 0.839411792 |
| 0.124503864 | 0.831000481 | 0.405973357 | 0.839411792 |

| | | | |
|---|---|---|---|
| 0.338342945 | -0.830994262 | 0.405976871 | 0.839411792 |
| 0.201816855 | 0.830956951 | 0.405997949 | 0.839411792 |
| 0.109096381 | 0.830921787 | 0.406017815 | 0.839411792 |
| 1.114250727 | 0.83087432 | 0.406044632 | 0.839424552 |
| 0.416401029 | -0.830715136 | 0.406134573 | 0.8395678 |
| 1.475528809 | -0.830636942 | 0.406178759 | 0.839616451 |
| 3.232921131 | -0.830592729 | 0.406203744 | 0.839623297 |
| 0.220351452 | 0.830539651 | 0.406233739 | 0.839623297 |
| 0.298124582 | -0.830521453 | 0.406244023 | 0.839623297 |
| 0.16576715 | 0.830466216 | 0.406275241 | 0.839645136 |
| 0.496423764 | -0.830357577 | 0.406336644 | 0.839729351 |
| 0.193326329 | -0.830147998 | 0.406455113 | 0.839931485 |
| 0.440707648 | -0.830017174 | 0.406529074 | 0.839961079 |
| 3.241609224 | 0.83001637 | 0.406529528 | 0.839961079 |
| 0.473736304 | 0.83001304 | 0.406531411 | 0.839961079 |
| 0.177149421 | 0.829897153 | 0.406596935 | 0.840023487 |
| 0.150246014 | 0.829833704 | 0.406632812 | 0.840023487 |
| 0.454240518 | -0.829790013 | 0.406657518 | 0.840023487 |
| 1.463562084 | 0.82978034 | 0.406662988 | 0.840023487 |
| 0.587638202 | 0.829707949 | 0.406703926 | 0.840023487 |
| 2.535360216 | 0.829683716 | 0.406717631 | 0.840023487 |
| 0.430924141 | -0.829682416 | 0.406718366 | 0.840023487 |
| 0.669901393 | 0.829667323 | 0.406726901 | 0.840023487 |
| 0.394335347 | -0.829609741 | 0.406759467 | 0.840041098 |
| 3.258926962 | -0.829579182 | 0.406776751 | 0.840041098 |
| 0.373050045 | 0.829533933 | 0.406802344 | 0.840051282 |
| 0.409332515 | 0.829471723 | 0.406837531 | 0.840081277 |
| 0.871228573 | -0.829385959 | 0.406886044 | 0.840138783 |
| 0.08319498 | -0.829211097 | 0.406984967 | 0.840260739 |
| 0.216519768 | -0.829208491 | 0.406986441 | 0.840260739 |
| 0.52031895 | -0.829160372 | 0.407013665 | 0.840274277 |
| 0.544695876 | 0.829001849 | 0.407103361 | 0.840330976 |
| 0.374371986 | -0.82898666 | 0.407111956 | 0.840330976 |
| 1.985312304 | 0.828966009 | 0.407123642 | 0.840330976 |
| 0.466865595 | -0.828863832 | 0.407181463 | 0.840330976 |
| 0.230658862 | 0.828843651 | 0.407192885 | 0.840330976 |
| 0.202632369 | -0.828724516 | 0.40726031 | 0.840330976 |
| 0.818618654 | -0.828722433 | 0.407261489 | 0.840330976 |
| 2.10132226 | -0.828708626 | 0.407269303 | 0.840330976 |
| 0.718579642 | -0.828690532 | 0.407279544 | 0.840330976 |
| 3.237174681 | -0.828674701 | 0.407288505 | 0.840330976 |
| 0.185963063 | -0.82864405 | 0.407305854 | 0.840330976 |
| 3.23739209 | 0.82863818 | 0.407309177 | 0.840330976 |
| 2.057797102 | -0.828637049 | 0.407309817 | 0.840330976 |
| 0.134017045 | -0.828542921 | 0.407363098 | 0.840398257 |

| | | | |
|---|---|---|---|
| 2.601660568 | -0.828452763 | 0.407414136 | 0.840450348 |
| 1.548011984 | 0.828425287 | 0.407429691 | 0.840450348 |
| 0.338922608 | -0.828351749 | 0.407471324 | 0.840493586 |
| 1.517427339 | -0.828302105 | 0.407499431 | 0.840508922 |
| 3.233742099 | -0.828201727 | 0.407556266 | 0.840551759 |
| 1.05766738 | -0.82817593 | 0.407570873 | 0.840551759 |
| 0.574029514 | 0.828136319 | 0.407593303 | 0.840551759 |
| 0.250480453 | 0.8280986 | 0.407614662 | 0.840551759 |
| 0.312006045 | 0.828082873 | 0.407623568 | 0.840551759 |
| 0.432722032 | 0.827993247 | 0.407674324 | 0.840559588 |
| 0.479327659 | -0.827964263 | 0.407690739 | 0.840559588 |
| 0.466581223 | 0.82793475 | 0.407707454 | 0.840559588 |
| 0.259548853 | -0.827930148 | 0.40771006 | 0.840559588 |
| 0.423404774 | 0.827867903 | 0.407745314 | 0.840570391 |
| 0.37038317 | 0.827840912 | 0.407760602 | 0.840570391 |
| 2.000832826 | -0.827811391 | 0.407777323 | 0.840570391 |
| 0.331351489 | -0.827752436 | 0.407810717 | 0.84058586 |
| 0.174019793 | -0.827725143 | 0.407826176 | 0.84058586 |
| 2.65711202 | -0.827553954 | 0.407923155 | 0.840687865 |
| 1.113117672 | 0.827536742 | 0.407932906 | 0.840687865 |
| 1.119379517 | 0.827528285 | 0.407937697 | 0.840687865 |
| 0.754411861 | -0.827482202 | 0.407963806 | 0.840699059 |
| 2.544807703 | 0.827317182 | 0.408057308 | 0.840849122 |
| 3.240899236 | -0.827251297 | 0.408094642 | 0.840883435 |
| 1.131328259 | 0.827118527 | 0.408169884 | 0.840995852 |
| 0.769141329 | 0.82704429 | 0.408211959 | 0.841000313 |
| 0.129141096 | -0.827041714 | 0.408213419 | 0.841000313 |
| 0.170579286 | -0.826981451 | 0.408247575 | 0.841028066 |
| 1.17451008 | 0.826909494 | 0.408288362 | 0.841069474 |
| 0.33886486 | 0.826871849 | 0.408309701 | 0.841070819 |
| 0.516797657 | -0.826816597 | 0.408341022 | 0.841092723 |
| 0.485416394 | -0.826702549 | 0.408405677 | 0.841183282 |
| 1.144161691 | 0.826629683 | 0.408446988 | 0.841221629 |
| 3.246189543 | 0.826596724 | 0.408465675 | 0.841221629 |
| 0.344846826 | 0.826417108 | 0.408567522 | 0.841275583 |
| 0.370817901 | 0.826390611 | 0.408582547 | 0.841275583 |
| 1.155101216 | 0.826360434 | 0.408599661 | 0.841275583 |
| 0.332579184 | -0.826345759 | 0.408607983 | 0.841275583 |
| 0.11105041 | -0.82633809 | 0.408612332 | 0.841275583 |
| 0.376557792 | 0.826298579 | 0.40863474 | 0.841275583 |
| 1.142080447 | 0.826295098 | 0.408636713 | 0.841275583 |
| 0.581747125 | -0.825958634 | 0.408827557 | 0.841625865 |
| 0.159917454 | 0.825623222 | 0.409017858 | 0.841940582 |
| 1.540081051 | 0.825616187 | 0.40902185 | 0.841940582 |
| 0.110352723 | -0.825444124 | 0.409119493 | 0.842098939 |

| | | | |
|---|---|---|---|
| 0.12576472 | 0.825400827 | 0.409144066 | 0.842106886 |
| 0.427317728 | -0.825354072 | 0.409170601 | 0.842114605 |
| 0.443584059 | 0.825321233 | 0.40918924 | 0.842114605 |
| 0.217327558 | 0.825196303 | 0.409260152 | 0.842166387 |
| 0.077563324 | 0.825118246 | 0.409304462 | 0.842166387 |
| 0.313930171 | 0.825079438 | 0.409326492 | 0.842166387 |
| 2.024231174 | 0.825072036 | 0.409330695 | 0.842166387 |
| 0.326308225 | 0.825071216 | 0.40933116 | 0.842166387 |
| 3.234601065 | 0.825057966 | 0.409338682 | 0.842166387 |
| 0.097749005 | -0.824918682 | 0.409417759 | 0.842211999 |
| 0.183351748 | 0.824909672 | 0.409422875 | 0.842211999 |
| 0.166756164 | 0.824890087 | 0.409433995 | 0.842211999 |
| 0.193688611 | -0.824872976 | 0.40944371 | 0.842211999 |
| 0.144751746 | -0.824808918 | 0.409480083 | 0.842244205 |
| 0.098966352 | -0.824752734 | 0.409511986 | 0.842254249 |
| 3.238058118 | 0.824679165 | 0.409553763 | 0.842254249 |
| 1.193097341 | -0.824668415 | 0.409559868 | 0.842254249 |
| 0.792757053 | -0.824546763 | 0.409628956 | 0.842254249 |
| 0.763160292 | 0.824543267 | 0.409630942 | 0.842254249 |
| 0.213962072 | -0.824520826 | 0.409643688 | 0.842254249 |
| 0.59798009 | 0.824517018 | 0.40964585 | 0.842254249 |
| 0.457104309 | -0.824508495 | 0.409650691 | 0.842254249 |
| 0.199576366 | -0.824378665 | 0.409724433 | 0.842363269 |
| 0.232310972 | -0.824284843 | 0.409777729 | 0.842388145 |
| 3.242769123 | -0.824271978 | 0.409785037 | 0.842388145 |
| 1.14574898 | 0.824247946 | 0.409798689 | 0.842388145 |
| 0.420036944 | 0.824144122 | 0.409857672 | 0.84245726 |
| 2.039741752 | -0.824114561 | 0.409874467 | 0.84245726 |
| 0.182130767 | -0.824079348 | 0.409894474 | 0.84245726 |
| 0.146440547 | -0.823983229 | 0.409949087 | 0.842491004 |
| 0.386640108 | 0.823977514 | 0.409952335 | 0.842491004 |
| 0.088541978 | 0.8239331 | 0.409977571 | 0.842499845 |
| 1.049226273 | 0.8238679 | 0.410014621 | 0.842499845 |
| 0.392031921 | 0.823832757 | 0.410034592 | 0.842499845 |
| 0.390930109 | -0.82382408 | 0.410039523 | 0.842499845 |
| 0.836586478 | -0.823711172 | 0.41010369 | 0.842589106 |
| 1.160620421 | -0.82361866 | 0.41015627 | 0.842654554 |
| 0.379511708 | -0.823509575 | 0.410218275 | 0.842726571 |
| 0.458495062 | -0.823422206 | 0.410267939 | 0.842726571 |
| 0.49002356 | -0.823405556 | 0.410277404 | 0.842726571 |
| 0.431532756 | -0.823405541 | 0.410277413 | 0.842726571 |
| 1.797668534 | 0.823374675 | 0.41029496 | 0.842726571 |
| 2.092673348 | 0.823329063 | 0.410320891 | 0.842737259 |
| 1.06612858 | -0.823268597 | 0.410355268 | 0.842765291 |
| 1.128840178 | -0.823208021 | 0.410389708 | 0.842793452 |

| | | | |
|---|---|---|---|
| 0.682614808 | 0.823117462 | 0.410441199 | 0.842808219 |
| 0.317222934 | -0.823107486 | 0.410446872 | 0.842808219 |
| 0.996128217 | 0.823080664 | 0.410462124 | 0.842808219 |
| 0.16636468 | 0.823037175 | 0.410486853 | 0.842808219 |
| 0.485568064 | -0.823013098 | 0.410500545 | 0.842808219 |
| 1.075138659 | 0.822688748 | 0.410685016 | 0.843103551 |
| 0.353166268 | -0.822687258 | 0.410685863 | 0.843103551 |
| 0.580378708 | -0.822494601 | 0.410795458 | 0.843253989 |
| 0.262331508 | 0.822476435 | 0.410805793 | 0.843253989 |
| 0.456577202 | 0.822428345 | 0.410833153 | 0.843253989 |
| 0.530309734 | -0.822412611 | 0.410842104 | 0.843253989 |
| 0.483155368 | 0.822334599 | 0.41088649 | 0.843272082 |
| 0.167759553 | 0.822324211 | 0.410892401 | 0.843272082 |
| 0.183657982 | 0.82223756 | 0.410941706 | 0.843330702 |
| 0.516062501 | -0.822157414 | 0.410987313 | 0.843372879 |
| 3.230999609 | -0.82208096 | 0.411030821 | 0.843372879 |
| 1.125980583 | 0.822072946 | 0.411035382 | 0.843372879 |
| 0.338006768 | 0.822055641 | 0.41104523 | 0.843372879 |
| 0.568323716 | 0.821991093 | 0.411081966 | 0.843384892 |
| 0.278156105 | -0.821954764 | 0.411102643 | 0.843384892 |
| 0.265523455 | -0.821936013 | 0.411113315 | 0.843384892 |
| 0.294561821 | 0.8217762 | 0.411204282 | 0.843462526 |
| 0.35857487 | 0.821769698 | 0.411207983 | 0.843462526 |
| 0.658262969 | -0.82172675 | 0.411232431 | 0.843462526 |
| 0.339626987 | 0.821723749 | 0.41123414 | 0.843462526 |
| 3.239207944 | 0.82154048 | 0.411338476 | 0.843633968 |
| 0.420526506 | 0.821423372 | 0.411405155 | 0.843679058 |
| 0.126426355 | 0.821420975 | 0.41140652 | 0.843679058 |
| 2.585408272 | -0.821356739 | 0.411443098 | 0.843679058 |
| 0.150909634 | -0.821341295 | 0.411451892 | 0.843679058 |
| 0.456309123 | 0.821319656 | 0.411464215 | 0.843679058 |
| 0.104255611 | 0.821221214 | 0.411520275 | 0.843688221 |
| 0.154214371 | -0.821178309 | 0.41154471 | 0.843688221 |
| 1.173343221 | 0.821165602 | 0.411551947 | 0.843688221 |
| 1.173343221 | 0.821165602 | 0.411551947 | 0.843688221 |
| 2.029335004 | -0.821129624 | 0.411572438 | 0.843688221 |
| 2.092516652 | -0.821014848 | 0.411637811 | 0.843748814 |
| 0.452780286 | 0.820962539 | 0.411667607 | 0.843748814 |
| 0.435698788 | 0.82093462 | 0.41168351 | 0.843748814 |
| 3.234331004 | 0.820931994 | 0.411685006 | 0.843748814 |
| 2.583319908 | -0.820853873 | 0.411729508 | 0.843772019 |
| 0.688402623 | -0.820839258 | 0.411737834 | 0.843772019 |
| 0.171243227 | 0.820756717 | 0.411784857 | 0.8437995 |
| 0.095946978 | -0.820677289 | 0.41183011 | 0.8437995 |
| 0.096440785 | 0.820644594 | 0.411848739 | 0.8437995 |

| | | | |
|---|---|---|---|
| 0.077964236 | -0.820641085 | 0.411850738 | 0.8437995 |
| 0.268980429 | 0.820633584 | 0.411855012 | 0.8437995 |
| 0.323375919 | -0.820575027 | 0.411888377 | 0.843825337 |
| 0.11880675 | 0.820515984 | 0.411922021 | 0.843851742 |
| 0.480099654 | 0.820401753 | 0.411987117 | 0.843931571 |
| 0.446578372 | 0.820326775 | 0.412029846 | 0.843931571 |
| 0.564486959 | 0.820306472 | 0.412041418 | 0.843931571 |
| 0.612162111 | -0.820301913 | 0.412044016 | 0.843931571 |
| 0.103609283 | 0.820243273 | 0.412077438 | 0.843957508 |
| 0.419877437 | -0.820104584 | 0.412156489 | 0.844032686 |
| 0.247218492 | -0.820066084 | 0.412178435 | 0.844032686 |
| 0.760032902 | 0.820026609 | 0.412200938 | 0.844032686 |
| 0.606769662 | -0.82000643 | 0.412212442 | 0.844032686 |
| 0.140584302 | -0.819944195 | 0.412247921 | 0.844032686 |
| 0.704182311 | -0.819863084 | 0.412294164 | 0.844032686 |
| 0.247288853 | -0.819854002 | 0.412299342 | 0.844032686 |
| 3.241625102 | 0.819830285 | 0.412312864 | 0.844032686 |
| 0.801895039 | 0.819820546 | 0.412318416 | 0.844032686 |
| 0.333090744 | -0.819796976 | 0.412331855 | 0.844032686 |
| 1.371639734 | -0.819778312 | 0.412342497 | 0.844032686 |
| 1.111626721 | 0.819657175 | 0.41241157 | 0.844122543 |
| 0.533676234 | -0.819628505 | 0.412427919 | 0.844122543 |
| 0.475936428 | 0.819581054 | 0.412454978 | 0.844122712 |
| 2.028947141 | 0.819555546 | 0.412469524 | 0.844122712 |
| 0.781212116 | 0.819488901 | 0.412507532 | 0.844126642 |
| 2.050059287 | 0.819479369 | 0.412512968 | 0.844126642 |
| 1.22692489 | 0.819394419 | 0.412561418 | 0.8441304 |
| 0.432150556 | -0.819369828 | 0.412575444 | 0.8441304 |
| 2.030002188 | -0.81930837 | 0.412610498 | 0.8441304 |
| 1.633066592 | 0.819260528 | 0.412637788 | 0.8441304 |
| 1.502549969 | 0.819144231 | 0.412704129 | 0.8441304 |
| 1.092289422 | 0.81913514 | 0.412709315 | 0.8441304 |
| 0.407381813 | 0.81913268 | 0.412710718 | 0.8441304 |
| 1.075531175 | -0.819109973 | 0.412723672 | 0.8441304 |
| 0.63904908 | 0.819065391 | 0.412749106 | 0.8441304 |
| 0.435159125 | 0.819054846 | 0.412755122 | 0.8441304 |
| 1.085940653 | 0.819040676 | 0.412763206 | 0.8441304 |
| 1.630038101 | -0.819039381 | 0.412763945 | 0.8441304 |
| 0.117260531 | 0.81893891 | 0.412821269 | 0.844178041 |
| 0.182533924 | -0.818880673 | 0.412854498 | 0.844178041 |
| 0.730771687 | 0.818858301 | 0.412867263 | 0.844178041 |
| 0.533536739 | 0.818852992 | 0.412870292 | 0.844178041 |
| 0.726541111 | 0.818790638 | 0.412905874 | 0.844208338 |
| 1.110317928 | -0.818723463 | 0.412944207 | 0.844244259 |
| 0.55280862 | 0.818551177 | 0.413042532 | 0.844396218 |

| | | | |
|---|---|---|---|
| 2.597267484 | 0.818520447 | 0.413060071 | 0.844396218 |
| 0.131043384 | -0.818418604 | 0.413118202 | 0.844472593 |
| 1.58964694 | 0.818287294 | 0.41319316 | 0.844568973 |
| 1.305601664 | -0.81826323 | 0.413206897 | 0.844568973 |
| 1.134523673 | -0.818055881 | 0.41332528 | 0.844746371 |
| 0.289383002 | 0.81798885 | 0.413363554 | 0.844746371 |
| 0.263902191 | 0.817963942 | 0.413377777 | 0.844746371 |
| 1.490987715 | -0.817954941 | 0.413382917 | 0.844746371 |
| 2.077094443 | -0.817929274 | 0.413397574 | 0.844746371 |
| 0.475255053 | -0.817649675 | 0.413557254 | 0.844956757 |
| 3.232474739 | 0.817617611 | 0.413575568 | 0.844956757 |
| 0.105346825 | -0.817562673 | 0.413606949 | 0.844956757 |
| 0.245283859 | 0.817530725 | 0.413625198 | 0.844956757 |
| 0.604101065 | -0.817529739 | 0.413625761 | 0.844956757 |
| 0.818985563 | 0.817504834 | 0.413639988 | 0.844956757 |
| 0.176873936 | 0.81746486 | 0.413662823 | 0.844956757 |
| 0.446082789 | 0.817449252 | 0.413671739 | 0.844956757 |
| 0.353607005 | 0.817421541 | 0.41368757 | 0.844956757 |
| 0.616754436 | 0.817348906 | 0.413729066 | 0.844970787 |
| 1.994975434 | 0.817336762 | 0.413736003 | 0.844970787 |
| 0.703968285 | -0.817190993 | 0.413819289 | 0.845024174 |
| 0.161665138 | 0.817169926 | 0.413831327 | 0.845024174 |
| 3.240948918 | -0.817102516 | 0.413869845 | 0.845024174 |
| 2.562193878 | -0.817072217 | 0.413887159 | 0.845024174 |
| 0.358171756 | -0.817057367 | 0.413895645 | 0.845024174 |
| 0.076573977 | 0.817044292 | 0.413903117 | 0.845024174 |
| 0.068907068 | -0.817036394 | 0.41390763 | 0.845024174 |
| 1.529763422 | -0.816854473 | 0.414011598 | 0.845193993 |
| 0.424995812 | 0.816655704 | 0.414125212 | 0.845383485 |
| 2.596504018 | 0.816613254 | 0.414149479 | 0.84538917 |
| 0.233297406 | -0.816574807 | 0.414171457 | 0.84538917 |
| 1.234468612 | 0.816492408 | 0.414218564 | 0.84538917 |
| 0.714518674 | 0.816425866 | 0.414256608 | 0.84538917 |
| 3.23711851 | -0.816347926 | 0.414301171 | 0.84538917 |
| 0.243576311 | -0.816315194 | 0.414319886 | 0.84538917 |
| 0.307118522 | -0.816292087 | 0.414333099 | 0.84538917 |
| 0.09991379 | 0.816284832 | 0.414337247 | 0.84538917 |
| 1.227006801 | 0.816260978 | 0.414350888 | 0.84538917 |
| 0.767426802 | 0.816213224 | 0.414378195 | 0.84538917 |
| 0.301590316 | -0.816202894 | 0.414384102 | 0.84538917 |
| 0.204548557 | 0.816193224 | 0.414389632 | 0.84538917 |
| 1.038738339 | 0.816162508 | 0.414407197 | 0.84538917 |
| 1.665772492 | -0.816141703 | 0.414419095 | 0.84538917 |
| 3.228581485 | -0.815960912 | 0.414522492 | 0.84555767 |
| 0.582575771 | -0.815880894 | 0.414568261 | 0.845608606 |

| | | | |
|---|---|---|---|
| 0.203497653 | -0.815821357 | 0.414602316 | 0.845635647 |
| 0.350501225 | -0.815664118 | 0.414692267 | 0.84574602 |
| 0.352751057 | -0.815654038 | 0.414698034 | 0.84574602 |
| 0.332679657 | 0.815614955 | 0.414720393 | 0.845749197 |
| 0.407284977 | -0.815402202 | 0.414842125 | 0.845900885 |
| 0.580695242 | 0.815392905 | 0.414847444 | 0.845900885 |
| 0.258244165 | 0.815319263 | 0.414889586 | 0.845900885 |
| 0.566027201 | 0.815311848 | 0.414893829 | 0.845900885 |
| 2.083795079 | 0.815303159 | 0.414898801 | 0.845900885 |
| 0.25216843 | -0.815198778 | 0.414958537 | 0.845943913 |
| 2.58100744 | 0.81519357 | 0.414961518 | 0.845943913 |
| 1.10041729 | -0.815101047 | 0.415014472 | 0.845970854 |
| 0.652250644 | 0.815052837 | 0.415042066 | 0.845970854 |
| 2.572623143 | -0.815051485 | 0.41504284 | 0.845970854 |
| 0.141315862 | -0.814990225 | 0.415077905 | 0.845970854 |
| 0.067848122 | -0.814983745 | 0.415081615 | 0.845970854 |
| 1.126516924 | 0.814952369 | 0.415099575 | 0.845970854 |
| 0.421560479 | 0.81486664 | 0.415148651 | 0.846028462 |
| 0.13835386 | 0.814755842 | 0.415212082 | 0.846109076 |
| 0.155970858 | -0.814641883 | 0.415277329 | 0.846109076 |
| 0.15543913 | -0.814638459 | 0.415279289 | 0.846109076 |
| 2.586867674 | -0.814592371 | 0.415305679 | 0.846109076 |
| 1.155152969 | -0.814563872 | 0.415321998 | 0.846109076 |
| 0.286496603 | -0.814534562 | 0.415338781 | 0.846109076 |
| 0.44682261 | -0.814507613 | 0.415354213 | 0.846109076 |
| 0.243059229 | -0.814471831 | 0.415374703 | 0.846109076 |
| 0.127803948 | -0.814469638 | 0.415375959 | 0.846109076 |
| 0.178478364 | -0.814422142 | 0.415403159 | 0.846109076 |
| 0.161039316 | -0.814397758 | 0.415417123 | 0.846109076 |
| 0.530510143 | -0.814308472 | 0.415468258 | 0.846170837 |
| 1.534208807 | 0.814261841 | 0.415494965 | 0.846178008 |
| 0.072290694 | 0.814215598 | 0.415521451 | 0.846178008 |
| 1.430698201 | 0.814187353 | 0.415537629 | 0.846178008 |
| 0.533650293 | -0.814116504 | 0.415578212 | 0.846178008 |
| 2.039376586 | -0.81410418 | 0.415585271 | 0.846178008 |
| 2.089472245 | -0.814084314 | 0.415596651 | 0.846178008 |
| 0.188968458 | -0.814009664 | 0.415639415 | 0.84618825 |
| 1.012928973 | -0.814002871 | 0.415643306 | 0.84618825 |
| 0.615242191 | -0.813879174 | 0.415714173 | 0.846269139 |
| 0.433434686 | -0.813860856 | 0.415724667 | 0.846269139 |
| 0.363049898 | -0.81376634 | 0.415778821 | 0.846337004 |
| 0.466544124 | -0.813724493 | 0.415802799 | 0.84634344 |
| 0.125375458 | 0.813620809 | 0.415862213 | 0.846422 |
| 1.162802904 | -0.813511545 | 0.41592483 | 0.84647813 |
| 0.231838117 | 0.813489811 | 0.415937285 | 0.84647813 |

| | | | |
|---|---|---|---|
| 1.075909985 | -0.813463701 | 0.41595225 | 0.84647813 |
| 1.564145457 | -0.813394044 | 0.415992173 | 0.846517006 |
| 0.162209918 | 0.813317488 | 0.416036053 | 0.846563928 |
| 0.181193361 | 0.813242557 | 0.416079004 | 0.84659984 |
| 0.172943643 | -0.813192119 | 0.416107917 | 0.84659984 |
| 1.551163417 | -0.813139215 | 0.416138245 | 0.84659984 |
| 0.361968761 | 0.813113789 | 0.416152821 | 0.84659984 |
| 0.286280328 | 0.81310508 | 0.416157814 | 0.84659984 |
| 0.2080043 | 0.813013545 | 0.416210292 | 0.846664235 |
| 0.644729729 | 0.812749003 | 0.416361979 | 0.846847602 |
| 2.564912832 | -0.81273876 | 0.416367854 | 0.846847602 |
| 0.493778403 | 0.812673642 | 0.416405197 | 0.846847602 |
| 0.257320345 | -0.812609447 | 0.416442014 | 0.846847602 |
| 1.177128416 | -0.812572861 | 0.416462996 | 0.846847602 |
| 0.17697021 | -0.81247134 | 0.416521226 | 0.846847602 |
| 1.618039197 | -0.812441538 | 0.41653832 | 0.846847602 |
| 1.702884726 | 0.812427711 | 0.416546251 | 0.846847602 |
| 0.088193725 | -0.812419289 | 0.416551082 | 0.846847602 |
| 1.070228903 | -0.812416784 | 0.416552519 | 0.846847602 |
| 3.237143599 | 0.812391089 | 0.416567258 | 0.846847602 |
| 0.27808314 | -0.812377502 | 0.416575052 | 0.846847602 |
| 0.201324642 | -0.812259455 | 0.41664277 | 0.846847602 |
| 0.330764182 | 0.812250583 | 0.41664786 | 0.846847602 |
| 0.125035757 | 0.812242935 | 0.416652248 | 0.846847602 |
| 0.210145305 | 0.812144184 | 0.416708903 | 0.846847602 |
| 0.53049192 | -0.812104337 | 0.416731765 | 0.846847602 |
| 0.270802932 | -0.812073524 | 0.416749444 | 0.846847602 |
| 1.131878819 | 0.81202618 | 0.416776609 | 0.846847602 |
| 0.312380787 | 0.812011619 | 0.416784965 | 0.846847602 |
| 3.245838856 | -0.812000989 | 0.416791064 | 0.846847602 |
| 0.063575722 | -0.81198577 | 0.416799797 | 0.846847602 |
| 0.297464736 | -0.811965942 | 0.416811175 | 0.846847602 |
| 1.502159728 | -0.811950639 | 0.416819956 | 0.846847602 |
| 0.485138893 | -0.811920622 | 0.416837181 | 0.846847602 |
| 0.54285806 | 0.811912265 | 0.416841976 | 0.846847602 |
| 0.710542638 | 0.81184418 | 0.416881048 | 0.846884663 |
| 0.602573544 | -0.811771762 | 0.416922608 | 0.846926774 |
| 0.091374481 | 0.811726555 | 0.416948554 | 0.846937165 |
| 0.863231474 | -0.811646063 | 0.416994752 | 0.846988691 |
| 0.228215438 | -0.811524254 | 0.41706467 | 0.84707494 |
| 0.393160516 | -0.811430116 | 0.41711871 | 0.84707494 |
| 0.254946384 | -0.811414823 | 0.41712749 | 0.84707494 |
| 0.46329988 | -0.811412535 | 0.417128803 | 0.84707494 |
| 0.257962741 | -0.811390618 | 0.417141385 | 0.84707494 |
| 0.427584095 | 0.811328876 | 0.417176832 | 0.847089256 |

| | | | |
|---|---|---|---|
| 0.35829329 | -0.811287846 | 0.417200388 | 0.847089256 |
| 0.461740843 | -0.811269469 | 0.417210939 | 0.847089256 |
| 2.005573108 | 0.811093037 | 0.417312244 | 0.847233103 |
| 0.124960393 | 0.8110735 | 0.417323463 | 0.847233103 |
| 0.490748243 | -0.810949633 | 0.417394596 | 0.847335204 |
| 0.059210671 | -0.810866378 | 0.417442411 | 0.847389961 |
| 3.241030994 | 0.810589901 | 0.417601218 | 0.847644188 |
| 0.448396993 | 0.810575756 | 0.417609344 | 0.847644188 |
| 1.075409498 | -0.810471396 | 0.417669298 | 0.847723559 |
| 0.699167739 | 0.810434165 | 0.417690688 | 0.847724655 |
| 1.052775888 | -0.810302358 | 0.417766421 | 0.847741086 |
| 2.601275267 | -0.810256842 | 0.417792574 | 0.847741086 |
| 0.633132985 | -0.810248854 | 0.417797164 | 0.847741086 |
| 0.121562153 | 0.810242789 | 0.417800649 | 0.847741086 |
| 0.178246401 | -0.810162787 | 0.417846622 | 0.847741086 |
| 2.558444789 | 0.810127208 | 0.417867068 | 0.847741086 |
| 0.974290911 | -0.81009814 | 0.417883773 | 0.847741086 |
| 1.542149037 | 0.810006945 | 0.417936184 | 0.847741086 |
| 0.206970527 | -0.809956704 | 0.41796506 | 0.847741086 |
| 2.718275972 | 0.809916796 | 0.417987998 | 0.847741086 |
| 2.718275972 | 0.809916796 | 0.417987998 | 0.847741086 |
| 2.718275972 | 0.809916796 | 0.417987998 | 0.847741086 |
| 1.996234348 | 0.809895386 | 0.418000304 | 0.847741086 |
| 0.409421601 | 0.809881557 | 0.418008253 | 0.847741086 |
| 0.254281863 | -0.809875834 | 0.418011543 | 0.847741086 |
| 0.214167224 | 0.809793571 | 0.418058828 | 0.84778976 |
| 3.240199454 | -0.809760742 | 0.4180777 | 0.84778976 |
| 0.182007324 | 0.809713645 | 0.418104774 | 0.84778976 |
| 0.115434799 | -0.80966589 | 0.418132227 | 0.84778976 |
| 0.916890397 | -0.809637967 | 0.41814828 | 0.84778976 |
| 0.649820644 | 0.809616446 | 0.418160653 | 0.84778976 |
| 0.189646177 | 0.809474715 | 0.418242141 | 0.847912689 |
| 0.639839982 | 0.809363544 | 0.418306066 | 0.847979507 |
| 0.263823669 | 0.809344855 | 0.418316812 | 0.847979507 |
| 0.618620599 | -0.80918164 | 0.418410674 | 0.848125027 |
| 0.425913626 | -0.809143356 | 0.418432692 | 0.848125027 |
| 0.814672626 | 0.809111213 | 0.418451179 | 0.848125027 |
| 0.218030277 | 0.809021776 | 0.418502621 | 0.848183796 |
| 0.454698372 | -0.808988263 | 0.418521898 | 0.848183796 |
| 2.558401502 | 0.808889007 | 0.418578993 | 0.848204961 |
| 0.162373298 | 0.808822239 | 0.418617402 | 0.848204961 |
| 0.114120532 | -0.808814034 | 0.418622123 | 0.848204961 |
| 0.168644179 | -0.808775816 | 0.418644109 | 0.848204961 |
| 0.291605445 | 0.808738166 | 0.41866577 | 0.848204961 |
| 0.217357996 | -0.808717298 | 0.418677776 | 0.848204961 |

| | | | |
|---|---|---|---|
| 0.487054064 | -0.808699493 | 0.41868802 | 0.848204961 |
| 0.149352355 | -0.808658707 | 0.418711486 | 0.848204961 |
| 0.326073812 | -0.80863369 | 0.41872588 | 0.848204961 |
| 0.199578603 | 0.808555203 | 0.418771041 | 0.848204961 |
| 0.187923824 | -0.808522237 | 0.41879001 | 0.848204961 |
| 0.30644939 | -0.808500871 | 0.418802305 | 0.848204961 |
| 2.582855143 | 0.808498713 | 0.418803546 | 0.848204961 |
| 1.199806922 | 0.808404494 | 0.418857766 | 0.848272516 |
| 0.208013542 | -0.808172962 | 0.418991021 | 0.848467806 |
| 1.551229838 | -0.808164428 | 0.418995932 | 0.848467806 |
| 2.588895653 | -0.808035572 | 0.419070105 | 0.848566404 |
| 2.067892547 | 0.808007327 | 0.419086364 | 0.848566404 |
| 0.114075627 | 0.80796022 | 0.419113483 | 0.848579054 |
| 2.558953962 | 0.807623606 | 0.419307293 | 0.848892582 |
| 0.289976886 | 0.807493031 | 0.419382488 | 0.848892582 |
| 0.573261037 | -0.807477657 | 0.419391342 | 0.848892582 |
| 0.147679837 | -0.807456876 | 0.41940331 | 0.848892582 |
| 0.088994641 | -0.807455128 | 0.419404317 | 0.848892582 |
| 3.259475984 | -0.807425651 | 0.419421294 | 0.848892582 |
| 1.128231746 | 0.807404342 | 0.419433566 | 0.848892582 |
| 2.546349756 | 0.807264343 | 0.419514203 | 0.848892582 |
| 0.330484813 | -0.807262953 | 0.419515003 | 0.848892582 |
| 0.564639052 | -0.807261346 | 0.419515929 | 0.848892582 |
| 0.679470956 | 0.807253064 | 0.419520699 | 0.848892582 |
| 0.260433222 | 0.807236996 | 0.419529955 | 0.848892582 |
| 0.392218316 | 0.807149381 | 0.419580425 | 0.848892582 |
| 0.679842742 | -0.807148506 | 0.419580929 | 0.848892582 |
| 0.73021097 | -0.807126275 | 0.419593736 | 0.848892582 |
| 0.232765752 | 0.80710043 | 0.419608624 | 0.848892582 |
| 0.189566098 | -0.807074999 | 0.419623275 | 0.848892582 |
| 0.112526929 | 0.806970871 | 0.419683265 | 0.8489717 |
| 1.170196589 | 0.806921391 | 0.419711774 | 0.84898713 |
| 0.555094387 | -0.806841757 | 0.419757658 | 0.849037703 |
| 0.217891153 | -0.806780655 | 0.419792867 | 0.849066678 |
| 0.392716768 | -0.806658512 | 0.419863253 | 0.849101255 |
| 0.266600744 | -0.806636993 | 0.419875654 | 0.849101255 |
| 0.075641039 | 0.806573517 | 0.419912237 | 0.849101255 |
| 0.238652381 | -0.806563988 | 0.419917729 | 0.849101255 |
| 2.090514899 | -0.806536157 | 0.419933769 | 0.849101255 |
| 0.452437486 | -0.806516052 | 0.419945356 | 0.849101255 |
| 2.544862971 | 0.806441396 | 0.419988386 | 0.849101255 |
| 2.025337607 | -0.80642865 | 0.419995733 | 0.849101255 |
| 0.102509765 | -0.806416646 | 0.420002652 | 0.849101255 |
| 0.283498937 | 0.806346297 | 0.420043203 | 0.849101255 |
| 0.366443385 | 0.806336035 | 0.420049118 | 0.849101255 |

| | | | |
|---|---|---|---|
| 0.130498965 | 0.806285103 | 0.420078478 | 0.849101255 |
| 2.565228018 | -0.806252646 | 0.420097188 | 0.849101255 |
| 0.499339681 | -0.806243714 | 0.420102338 | 0.849101255 |
| 1.143031391 | 0.806070319 | 0.420202304 | 0.849194988 |
| 1.511058182 | 0.806063309 | 0.420206346 | 0.849194988 |
| 0.193079051 | 0.806030319 | 0.420225368 | 0.849194988 |
| 0.223174212 | 0.806018367 | 0.420232259 | 0.849194988 |
| 1.153099524 | 0.805960038 | 0.420265892 | 0.849220746 |
| 0.063153289 | 0.805842083 | 0.420333909 | 0.849279882 |
| 2.118372829 | 0.805836838 | 0.420336934 | 0.849279882 |
| 0.650082197 | -0.805783362 | 0.420367773 | 0.849299986 |
| 2.566467414 | -0.805674373 | 0.42043063 | 0.849384772 |
| 0.703711638 | -0.805350409 | 0.4206175 | 0.849524832 |
| 0.447549717 | -0.805308629 | 0.420641604 | 0.849524832 |
| 0.539639335 | 0.805306098 | 0.420643064 | 0.849524832 |
| 1.205173922 | 0.805278869 | 0.420658773 | 0.849524832 |
| 0.254490084 | -0.805235603 | 0.420683735 | 0.849524832 |
| 0.692657209 | 0.805217687 | 0.420694072 | 0.849524832 |
| 1.693059688 | 0.805206983 | 0.420700247 | 0.849524832 |
| 1.487959516 | 0.805187133 | 0.420711701 | 0.849524832 |
| 0.449534859 | 0.805183471 | 0.420713813 | 0.849524832 |
| 0.264419876 | -0.805151838 | 0.420732065 | 0.849524832 |
| 0.35780717 | 0.805133505 | 0.420742643 | 0.849524832 |
| 0.640602407 | 0.805100755 | 0.42076154 | 0.849524832 |
| 2.045217445 | 0.805049346 | 0.420791205 | 0.849524832 |
| 0.812165834 | 0.805047139 | 0.420792478 | 0.849524832 |
| 0.612935784 | -0.804937982 | 0.420855469 | 0.849609814 |
| 0.196473984 | -0.804852492 | 0.420904806 | 0.849667227 |
| 1.520558772 | -0.80480668 | 0.420931246 | 0.849678414 |
| 2.536756357 | 0.804750455 | 0.420963697 | 0.849678469 |
| 1.1621185 | 0.804727063 | 0.420977199 | 0.849678469 |
| 0.274775305 | 0.80469801 | 0.420993968 | 0.849678469 |
| 0.238550913 | -0.804616111 | 0.421041242 | 0.849706787 |
| 1.609740171 | -0.804601291 | 0.421049797 | 0.849706787 |
| 0.756261448 | -0.804531774 | 0.421089927 | 0.849741874 |
| 0.11080445 | 0.804498764 | 0.421108983 | 0.849741874 |
| 0.59159738 | -0.804356415 | 0.421191165 | 0.849865528 |
| 0.115689331 | 0.804308505 | 0.421218827 | 0.849879165 |
| 2.012789067 | 0.804223464 | 0.42126793 | 0.849935306 |
| 0.19278051 | 0.80418791 | 0.42128846 | 0.849935306 |
| 0.589758504 | -0.804094221 | 0.421342562 | 0.850002277 |
| 1.13198228 | 0.804014295 | 0.421388719 | 0.850022135 |
| 0.077938334 | -0.804004772 | 0.421394219 | 0.850022135 |
| 0.38886538 | -0.803846574 | 0.421485588 | 0.850164263 |
| 0.118416811 | 0.803568269 | 0.421646355 | 0.850388193 |

| | | | |
|---|---|---|---|
| 1.102450838 | 0.803509022 | 0.421680584 | 0.850388193 |
| 0.329707457 | 0.803478645 | 0.421698135 | 0.850388193 |
| 0.22190442 | -0.803454822 | 0.421711899 | 0.850388193 |
| 2.064631845 | -0.803443033 | 0.421718711 | 0.850388193 |
| 0.304612424 | 0.803437167 | 0.4217221 | 0.850388193 |
| 2.598595219 | -0.80333082 | 0.421783549 | 0.850443644 |
| 0.569620173 | -0.803317176 | 0.421791433 | 0.850443644 |
| 0.264361019 | -0.803190056 | 0.421864892 | 0.850512796 |
| 1.047831099 | -0.803185426 | 0.421867568 | 0.850512796 |
| 1.597293538 | -0.803024822 | 0.421960388 | 0.850625344 |
| 0.498745219 | -0.802964714 | 0.42199513 | 0.850625344 |
| 2.555702606 | -0.802854457 | 0.422058862 | 0.850625344 |
| 1.574818963 | 0.802813319 | 0.422082643 | 0.850625344 |
| 0.25674675 | -0.802809853 | 0.422084646 | 0.850625344 |
| 0.296260898 | 0.802768631 | 0.422108476 | 0.850625344 |
| 1.256508585 | -0.802647948 | 0.422178247 | 0.850625344 |
| 0.102797515 | 0.802595217 | 0.422208734 | 0.850625344 |
| 0.25724442 | 0.802592317 | 0.42221041 | 0.850625344 |
| 0.28254255 | -0.802581676 | 0.422216563 | 0.850625344 |
| 0.391461923 | 0.802549343 | 0.422235257 | 0.850625344 |
| 0.159925516 | 0.802504685 | 0.422261079 | 0.850625344 |
| 1.644687825 | -0.802491459 | 0.422268727 | 0.850625344 |
| 0.494390892 | -0.802486947 | 0.422271336 | 0.850625344 |
| 0.47227125 | 0.802384126 | 0.422330793 | 0.850625344 |
| 3.227981371 | 0.802381571 | 0.42233227 | 0.850625344 |
| 2.054195912 | -0.802363147 | 0.422342924 | 0.850625344 |
| 0.712243905 | 0.802355231 | 0.422347502 | 0.850625344 |
| 0.256626437 | -0.802298982 | 0.422380031 | 0.850625344 |
| 0.147413077 | 0.802277349 | 0.422392542 | 0.850625344 |
| 0.155881778 | -0.802270475 | 0.422396517 | 0.850625344 |
| 0.180138771 | -0.802269476 | 0.422397095 | 0.850625344 |
| 0.12578168 | -0.80222424 | 0.422423257 | 0.850625344 |
| 0.208618731 | -0.802115697 | 0.422486036 | 0.850625344 |
| 0.705405945 | 0.802089975 | 0.422500913 | 0.850625344 |
| 0.200614575 | 0.802069406 | 0.422512811 | 0.850625344 |
| 0.438392208 | -0.802058308 | 0.422519231 | 0.850625344 |
| 0.134559362 | -0.80189321 | 0.422614734 | 0.850625344 |
| 1.542943295 | -0.80187199 | 0.42262701 | 0.850625344 |
| 0.144010151 | -0.801865507 | 0.422630761 | 0.850625344 |
| 0.245871257 | -0.801852587 | 0.422638235 | 0.850625344 |
| 0.273403832 | -0.801838698 | 0.42264627 | 0.850625344 |
| 1.16382042 | 0.801810251 | 0.422662728 | 0.850625344 |
| 1.981211056 | 0.80173253 | 0.422707694 | 0.850625344 |
| 0.147381903 | -0.801731109 | 0.422708517 | 0.850625344 |
| 0.364438351 | -0.801696736 | 0.422728405 | 0.850625344 |

| | | | |
|---|---|---|---|
| 0.306795491 | 0.801689304 | 0.422732705 | 0.850625344 |
| 1.101241008 | -0.801633055 | 0.422765251 | 0.850625344 |
| 0.334436398 | -0.801615046 | 0.422775671 | 0.850625344 |
| 3.241363146 | -0.80160777 | 0.422779882 | 0.850625344 |
| 0.897207302 | -0.801567318 | 0.422803289 | 0.850625344 |
| 0.201460003 | -0.801503228 | 0.422840376 | 0.850625344 |
| 0.123531664 | 0.801501513 | 0.422841369 | 0.850625344 |
| 0.139481084 | -0.801440625 | 0.422876604 | 0.850625344 |
| 0.130077613 | 0.801383115 | 0.422909887 | 0.850625344 |
| 0.138354773 | -0.801357549 | 0.422924683 | 0.850625344 |
| 0.2388422 | -0.80134724 | 0.42293065 | 0.850625344 |
| 0.116681845 | -0.801333442 | 0.422938635 | 0.850625344 |
| 0.498000926 | 0.80131632 | 0.422948545 | 0.850625344 |
| 1.314418048 | 0.801233597 | 0.422996424 | 0.850679558 |
| 0.346247043 | 0.801119199 | 0.423062642 | 0.850733539 |
| 0.304233326 | 0.801101305 | 0.423073001 | 0.850733539 |
| 1.278370842 | -0.801036585 | 0.423110467 | 0.850733539 |
| 1.019142103 | -0.801020709 | 0.423119657 | 0.850733539 |
| 0.572427866 | 0.801006493 | 0.423127887 | 0.850733539 |
| 1.010874777 | 0.800912108 | 0.42318253 | 0.850792129 |
| 2.594664992 | -0.80088387 | 0.423198879 | 0.850792129 |
| 0.222790272 | 0.800819945 | 0.423235891 | 0.850824467 |
| 0.671793091 | -0.800652374 | 0.423332921 | 0.85094325 |
| 0.149291903 | -0.800645613 | 0.423336837 | 0.85094325 |
| 1.570013179 | 0.800532349 | 0.423402429 | 0.850972202 |
| 0.49226567 | -0.800477903 | 0.423433961 | 0.850972202 |
| 1.179987012 | 0.800441208 | 0.423455214 | 0.850972202 |
| 0.654116293 | 0.800428791 | 0.423462405 | 0.850972202 |
| 1.4982394 | -0.800412111 | 0.423472066 | 0.850972202 |
| 0.206007408 | -0.800388865 | 0.423485531 | 0.850972202 |
| 0.301588926 | 0.800311108 | 0.423530569 | 0.850972202 |
| 1.231582865 | -0.800285144 | 0.423545608 | 0.850972202 |
| 0.268110184 | -0.800269153 | 0.423554872 | 0.850972202 |
| 0.09591741 | -0.800259366 | 0.42356054 | 0.850972202 |
| 1.0678402 | 0.800211023 | 0.423588544 | 0.850986413 |
| 2.054990595 | 0.80011432 | 0.423644565 | 0.851003831 |
| 0.427433482 | -0.800098983 | 0.42365345 | 0.851003831 |
| 0.163329655 | -0.800087666 | 0.423660007 | 0.851003831 |
| 0.432139495 | -0.799944914 | 0.423742714 | 0.851127915 |
| 0.261194172 | -0.799883036 | 0.423778567 | 0.851155106 |
| 0.59311799 | -0.799761891 | 0.423848766 | 0.851155106 |
| 1.365557719 | -0.799736948 | 0.423863221 | 0.851155106 |
| 0.191657695 | 0.799691965 | 0.42388929 | 0.851155106 |
| 2.598172265 | -0.799664194 | 0.423905384 | 0.851155106 |
| 0.348098222 | -0.799649982 | 0.42391362 | 0.851155106 |

| | | | |
|---|---|---|---|
| 0.679326451 | -0.799648995 | 0.423914192 | 0.851155106 |
| 0.192419214 | -0.79962571 | 0.423927687 | 0.851155106 |
| 0.863065515 | 0.799596421 | 0.423944662 | 0.851155106 |
| 0.147261219 | 0.799309896 | 0.424110742 | 0.851446502 |
| 0.182394232 | 0.799177597 | 0.42418744 | 0.851525506 |
| 0.46357826 | -0.799157065 | 0.424199344 | 0.851525506 |
| 0.227106889 | 0.79913364 | 0.424212925 | 0.851525506 |
| 0.401530182 | -0.798853737 | 0.424375227 | 0.85180924 |
| 0.303170051 | 0.798773132 | 0.424421973 | 0.85184257 |
| 0.522386725 | 0.798752851 | 0.424433735 | 0.85184257 |
| 0.765619563 | -0.798573471 | 0.424537775 | 0.85194002 |
| 1.005964563 | 0.798543898 | 0.42455493 | 0.85194002 |
| 0.148309461 | 0.798525478 | 0.424565614 | 0.85194002 |
| 3.23781279 | 0.798514391 | 0.424572045 | 0.85194002 |
| 0.624104772 | -0.798461033 | 0.424602997 | 0.85194002 |
| 0.384666572 | -0.798452388 | 0.424608012 | 0.85194002 |
| 0.120509637 | -0.798408415 | 0.424633521 | 0.851949159 |
| 1.544937253 | 0.798244787 | 0.424728452 | 0.85205633 |
| 0.225892446 | -0.798244098 | 0.424728852 | 0.85205633 |
| 1.97695339 | 0.798086572 | 0.424820253 | 0.852197644 |
| 0.248831124 | -0.798050256 | 0.424841327 | 0.852197871 |
| 1.188071815 | 0.797962443 | 0.424892285 | 0.852253296 |
| 0.198591362 | -0.797930401 | 0.42491088 | 0.852253296 |
| 1.05494519 | 0.797841873 | 0.424962258 | 0.8523143 |
| 1.200479727 | -0.797560497 | 0.425125582 | 0.8525745 |
| 0.509745269 | 0.797546114 | 0.425133932 | 0.8525745 |
| 2.021711727 | 0.797492326 | 0.425165158 | 0.852582037 |
| 1.597729507 | 0.797467399 | 0.42517963 | 0.852582037 |
| 2.055716377 | -0.797427061 | 0.425203048 | 0.852586948 |
| 0.350106383 | 0.797386388 | 0.425226662 | 0.852592249 |
| 0.138599783 | 0.797269939 | 0.425294275 | 0.852613467 |
| 0.113402316 | 0.797264517 | 0.425297423 | 0.852613467 |
| 0.387165553 | -0.797259811 | 0.425300156 | 0.852613467 |
| 0.540326869 | 0.797038386 | 0.425428738 | 0.852723243 |
| 0.200758138 | -0.79702487 | 0.425436588 | 0.852723243 |
| 0.349818444 | -0.79701931 | 0.425439817 | 0.852723243 |
| 3.229194811 | 0.796996665 | 0.425452968 | 0.852723243 |
| 0.461004717 | 0.796916965 | 0.425499258 | 0.852723243 |
| 1.546514078 | -0.796907769 | 0.425504598 | 0.852723243 |
| 0.341593924 | -0.796873367 | 0.42552458 | 0.852723243 |
| 0.26546461 | -0.796857228 | 0.425533954 | 0.852723243 |
| 0.412868799 | 0.796840498 | 0.425543672 | 0.852723243 |
| 0.475228374 | 0.796746448 | 0.425598302 | 0.8527712 |
| 1.125647693 | 0.796727081 | 0.425609552 | 0.8527712 |
| 1.546471398 | 0.796592697 | 0.42568762 | 0.852774334 |

| | | | |
|---|---|---|---|
| 2.044864375 | -0.796583137 | 0.425693174 | 0.852774334 |
| 2.544483532 | -0.796582085 | 0.425693786 | 0.852774334 |
| 0.224619174 | -0.79657997 | 0.425695014 | 0.852774334 |
| 1.124752878 | 0.796525678 | 0.425726556 | 0.852795503 |
| 2.057912802 | -0.796407447 | 0.425795251 | 0.852889587 |
| 1.079599535 | 0.796355297 | 0.425825553 | 0.852889587 |
| 0.245830494 | 0.796336535 | 0.425836456 | 0.852889587 |
| 3.237187191 | 0.796164475 | 0.425936443 | 0.852904111 |
| 1.12308069 | -0.796154867 | 0.425942027 | 0.852904111 |
| 0.31836153 | -0.796144475 | 0.425948066 | 0.852904111 |
| 0.405993203 | 0.796129903 | 0.425956535 | 0.852904111 |
| 2.62425737 | -0.796102493 | 0.425972465 | 0.852904111 |
| 0.466463518 | 0.796072605 | 0.425989836 | 0.852904111 |
| 0.307370336 | -0.796038551 | 0.426009629 | 0.852904111 |
| 0.219153628 | -0.796035284 | 0.426011528 | 0.852904111 |
| 3.237298013 | -0.795943702 | 0.426064759 | 0.852968682 |
| 0.400814962 | 0.795906461 | 0.426086406 | 0.852970019 |
| 1.198766586 | -0.795844923 | 0.426122177 | 0.852971484 |
| 3.237526881 | 0.795833021 | 0.426129096 | 0.852971484 |
| 0.231442772 | 0.79563667 | 0.426243246 | 0.853069357 |
| 0.424980607 | -0.795624674 | 0.426250221 | 0.853069357 |
| 1.117079449 | 0.795611815 | 0.426257697 | 0.853069357 |
| 0.143917709 | -0.795604556 | 0.426261918 | 0.853069357 |
| 0.329855883 | -0.795556744 | 0.426289717 | 0.853083001 |
| 0.178565913 | -0.795510707 | 0.426316485 | 0.853094578 |
| 0.144129926 | 0.795415052 | 0.426372107 | 0.853118689 |
| 0.733399743 | -0.795393749 | 0.426384495 | 0.853118689 |
| 0.615374233 | -0.795359052 | 0.426404672 | 0.853118689 |
| 0.356010669 | -0.795327683 | 0.426422914 | 0.853118689 |
| 1.523668595 | 0.795309571 | 0.426433448 | 0.853118689 |
| 0.346582123 | 0.795214054 | 0.426488998 | 0.853134779 |
| 2.038313179 | -0.795192885 | 0.42650131 | 0.853134779 |
| 2.04828206 | 0.795187504 | 0.42650444 | 0.853134779 |
| 0.353935794 | -0.795120597 | 0.426543354 | 0.853170645 |
| 1.162435684 | -0.795030246 | 0.426595908 | 0.853184602 |
| 3.23861499 | -0.794998966 | 0.426614104 | 0.853184602 |
| 0.47969987 | -0.794916266 | 0.426662211 | 0.853184602 |
| 0.295963417 | 0.794907384 | 0.426667378 | 0.853184602 |
| 1.13001048 | -0.794903122 | 0.426669858 | 0.853184602 |
| 0.257870764 | -0.794873244 | 0.42668724 | 0.853184602 |
| 0.474433077 | -0.794856083 | 0.426697223 | 0.853184602 |
| 0.233731079 | 0.794763856 | 0.42675088 | 0.853232461 |
| 0.17049933 | 0.794742801 | 0.42676313 | 0.853232461 |
| 0.400462298 | 0.794608791 | 0.426841103 | 0.853321387 |
| 1.122065819 | 0.794585277 | 0.426854786 | 0.853321387 |

| | | | |
| --- | --- | --- | --- |
| 0.562413907 | -0.794558148 | 0.426870571 | 0.853321387 |
| 0.581786378 | 0.794340117 | 0.426997456 | 0.853528537 |
| 1.53669634 | 0.794307939 | 0.427016183 | 0.853528537 |
| 0.217239084 | 0.794172837 | 0.427094819 | 0.85364375 |
| 0.240843933 | -0.794017791 | 0.427185074 | 0.853742824 |
| 0.62485504 | -0.794015541 | 0.427186384 | 0.853742824 |
| 0.135289596 | 0.793851847 | 0.427281685 | 0.853889741 |
| 0.18153656 | -0.793817127 | 0.427301901 | 0.853889741 |
| 0.277746787 | 0.793616793 | 0.427418553 | 0.853995626 |
| 1.601124528 | 0.79361326 | 0.42742061 | 0.853995626 |
| 1.033028502 | -0.793515074 | 0.42747779 | 0.853995626 |
| 0.26044948 | -0.793422318 | 0.427531812 | 0.853995626 |
| 0.162000116 | 0.793384921 | 0.427553594 | 0.853995626 |
| 0.444563733 | 0.793362313 | 0.427566761 | 0.853995626 |
| 0.476530232 | 0.793332016 | 0.427584408 | 0.853995626 |
| 0.632756295 | -0.793330026 | 0.427585568 | 0.853995626 |
| 0.2261577 | 0.793298306 | 0.427604043 | 0.853995626 |
| 0.459588941 | -0.793244571 | 0.427635344 | 0.853995626 |
| 1.553289883 | 0.793198423 | 0.427662226 | 0.853995626 |
| 1.597426183 | -0.793177808 | 0.427674235 | 0.853995626 |
| 0.265364226 | 0.793111523 | 0.42771285 | 0.853995626 |
| 2.542612968 | -0.793105346 | 0.427716449 | 0.853995626 |
| 0.408831896 | 0.793042703 | 0.427752943 | 0.853995626 |
| 0.291904407 | 0.793031571 | 0.427759429 | 0.853995626 |
| 0.576355152 | -0.792985599 | 0.427786213 | 0.853995626 |
| 1.987690674 | 0.792982102 | 0.427788251 | 0.853995626 |
| 0.370311808 | -0.792978255 | 0.427790492 | 0.853995626 |
| 0.440139124 | -0.792950165 | 0.427806858 | 0.853995626 |
| 0.306980282 | -0.792911203 | 0.42782956 | 0.853995626 |
| 0.42310534 | -0.792871648 | 0.427852608 | 0.853995626 |
| 0.37227502 | -0.792835868 | 0.427873456 | 0.853995626 |
| 0.206839489 | -0.792830841 | 0.427876385 | 0.853995626 |
| 0.36444245 | -0.792824643 | 0.427879997 | 0.853995626 |
| 0.114519253 | 0.792761937 | 0.427916536 | 0.854026632 |
| 2.5766316 | 0.792357555 | 0.428152221 | 0.854455063 |
| 0.577459385 | 0.79226313 | 0.428207265 | 0.85452297 |
| 2.546083249 | 0.792176571 | 0.428257727 | 0.854574726 |
| 1.116237659 | -0.792146537 | 0.428275238 | 0.854574726 |
| 0.772114258 | -0.792088364 | 0.428309154 | 0.854575867 |
| 3.237001915 | -0.792073455 | 0.428317847 | 0.854575867 |
| 1.166941148 | -0.792033448 | 0.428341174 | 0.854580472 |
| 0.776502562 | 0.791793869 | 0.428480878 | 0.854817249 |
| 0.281187358 | 0.791675114 | 0.428550137 | 0.854842838 |
| 1.554877586 | -0.791663743 | 0.428556768 | 0.854842838 |
| 0.395695172 | -0.791663723 | 0.42855678 | 0.854842838 |

| | | | |
|---|---|---|---|
| 1.026881305 | 0.79156329 | 0.428615359 | 0.854882328 |
| 3.23164233 | 0.791539455 | 0.428629262 | 0.854882328 |
| 0.500892604 | -0.791521635 | 0.428639656 | 0.854882328 |
| 0.190616975 | -0.791431544 | 0.428692209 | 0.854945202 |
| 0.247436839 | 0.791362397 | 0.428732547 | 0.85498371 |
| 0.176118607 | 0.791302301 | 0.428767606 | 0.855011689 |
| 0.185158952 | -0.79123237 | 0.428808405 | 0.855018462 |
| 0.16045827 | 0.791224389 | 0.428813062 | 0.855018462 |
| 1.279844028 | 0.791154334 | 0.428853936 | 0.855058029 |
| 2.036550709 | -0.791061775 | 0.428907944 | 0.855103132 |
| 0.405896656 | 0.791043478 | 0.42891862 | 0.855103132 |
| 0.214326714 | 0.790966706 | 0.42896342 | 0.855107024 |
| 2.051719085 | 0.790917566 | 0.428992097 | 0.855107024 |
| 0.212254973 | 0.790894928 | 0.429005308 | 0.855107024 |
| 0.137053818 | 0.790886807 | 0.429010048 | 0.855107024 |
| 0.278082104 | -0.790859934 | 0.429025731 | 0.855107024 |
| 0.099437355 | -0.790709991 | 0.429113244 | 0.855216309 |
| 0.341412325 | 0.79069391 | 0.429122631 | 0.855216309 |
| 0.244873939 | -0.790513504 | 0.429227939 | 0.855326643 |
| 0.36642189 | -0.790418624 | 0.429283329 | 0.855326643 |
| 0.490642347 | 0.790268467 | 0.429370998 | 0.855326643 |
| 0.254505634 | -0.790250939 | 0.429381233 | 0.855326643 |
| 1.595394723 | 0.790248233 | 0.429382813 | 0.855326643 |
| 2.568715239 | 0.790223076 | 0.429397502 | 0.855326643 |
| 0.239050969 | -0.79019338 | 0.429414841 | 0.855326643 |
| 0.33855064 | -0.790134445 | 0.429449255 | 0.855326643 |
| 0.234147791 | 0.790119312 | 0.429458092 | 0.855326643 |
| 0.237076667 | -0.790051616 | 0.429497625 | 0.855326643 |
| 1.102561489 | -0.790009414 | 0.429522271 | 0.855326643 |
| 3.233306046 | -0.789993353 | 0.42953165 | 0.855326643 |
| 0.279770436 | -0.789965606 | 0.429547855 | 0.855326643 |
| 0.204489262 | -0.789950942 | 0.429556419 | 0.855326643 |
| 1.099321043 | 0.789927032 | 0.429570384 | 0.855326643 |
| 0.113223028 | 0.789921485 | 0.429573623 | 0.855326643 |
| 1.649194305 | -0.789884876 | 0.429595005 | 0.855326643 |
| 0.665111158 | -0.789880847 | 0.429597358 | 0.855326643 |
| 2.016387954 | 0.789853918 | 0.429613086 | 0.855326643 |
| 0.236021502 | -0.78984451 | 0.429618581 | 0.855326643 |
| 0.257179954 | 0.789806995 | 0.429640494 | 0.855326643 |
| 0.527369387 | -0.789745255 | 0.429676556 | 0.855326643 |
| 1.098324622 | -0.789743183 | 0.429677767 | 0.855326643 |
| 0.727272121 | -0.789734423 | 0.429682883 | 0.855326643 |
| 0.568870113 | -0.789655412 | 0.429729038 | 0.855376638 |
| 0.479703843 | -0.789598634 | 0.429762206 | 0.855377913 |
| 0.603515925 | -0.789582289 | 0.429771755 | 0.855377913 |

| | | | |
|---|---|---|---|
| 1.087309497 | 0.789486704 | 0.429827598 | 0.855447182 |
| 1.574582579 | -0.789322427 | 0.429923582 | 0.855527605 |
| 0.144677957 | 0.789239514 | 0.429972031 | 0.855527605 |
| 0.607991844 | 0.789175716 | 0.430009313 | 0.855527605 |
| 2.638440806 | -0.789167872 | 0.430013897 | 0.855527605 |
| 1.574661939 | 0.789142897 | 0.430028492 | 0.855527605 |
| 0.256247039 | 0.789140997 | 0.430029602 | 0.855527605 |
| 0.53765871 | -0.789113883 | 0.430045449 | 0.855527605 |
| 0.334411837 | -0.789099478 | 0.430053867 | 0.855527605 |
| 1.193127361 | 0.789093457 | 0.430057386 | 0.855527605 |
| 2.030411888 | 0.788975238 | 0.43012648 | 0.855534346 |
| 0.107181358 | 0.788911195 | 0.430163912 | 0.855534346 |
| 2.045876991 | 0.788878783 | 0.430182857 | 0.855534346 |
| 0.392115557 | 0.788795073 | 0.43023179 | 0.855534346 |
| 0.727880714 | 0.788738524 | 0.430264847 | 0.855534346 |
| 2.584419732 | -0.788705777 | 0.430283991 | 0.855534346 |
| 0.431255371 | 0.788642608 | 0.43032092 | 0.855534346 |
| 0.732805648 | -0.788637663 | 0.430323812 | 0.855534346 |
| 0.258256826 | -0.788625008 | 0.43033121 | 0.855534346 |
| 0.732641592 | -0.788619683 | 0.430334323 | 0.855534346 |
| 0.732641592 | -0.788619683 | 0.430334323 | 0.855534346 |
| 0.732641592 | -0.788619683 | 0.430334323 | 0.855534346 |
| 0.732641592 | -0.788619683 | 0.430334323 | 0.855534346 |
| 0.350496498 | -0.788581061 | 0.430356904 | 0.855537404 |
| 1.154377795 | -0.7884072 | 0.43045856 | 0.85556731 |
| 0.659250166 | 0.788372267 | 0.430478988 | 0.85556731 |
| 0.243651355 | -0.788309337 | 0.430515787 | 0.85556731 |
| 1.170065146 | -0.788297597 | 0.430522653 | 0.85556731 |
| 0.184785286 | 0.788239551 | 0.430556599 | 0.85556731 |
| 0.360824853 | -0.78821278 | 0.430572255 | 0.85556731 |
| 1.115877603 | -0.78820793 | 0.430575092 | 0.85556731 |
| 2.021471246 | -0.788183098 | 0.430589614 | 0.85556731 |
| 1.189329792 | -0.788156579 | 0.430605124 | 0.85556731 |
| 0.119614313 | 0.788153102 | 0.430607158 | 0.85556731 |
| 0.604489865 | -0.788135837 | 0.430617255 | 0.85556731 |
| 2.636607688 | -0.788081471 | 0.430649052 | 0.85556731 |
| 0.121698042 | 0.788070401 | 0.430655527 | 0.85556731 |
| 0.468757134 | 0.788051556 | 0.43066655 | 0.85556731 |
| 0.283462553 | 0.787896329 | 0.430757349 | 0.85566583 |
| 0.084845959 | -0.787872432 | 0.430771328 | 0.85566583 |
| 0.359695752 | -0.787858842 | 0.430779278 | 0.85566583 |
| 2.068903603 | -0.787766977 | 0.430833021 | 0.855669112 |
| 0.604121413 | 0.787722725 | 0.43085891 | 0.855669112 |
| 0.108871586 | 0.787704261 | 0.430869712 | 0.855669112 |
| 0.812672352 | -0.787703215 | 0.430870324 | 0.855669112 |

| | | | |
|---|---|---|---|
| 0.276200673 | 0.787607509 | 0.430926321 | 0.855669112 |
| 2.556916481 | -0.787497707 | 0.43099057 | 0.855669112 |
| 0.679845497 | 0.787482471 | 0.430999486 | 0.855669112 |
| 0.146158834 | 0.787474717 | 0.431004023 | 0.855669112 |
| 0.213118701 | -0.787453582 | 0.431016391 | 0.855669112 |
| 0.189614823 | -0.787413352 | 0.431039933 | 0.855669112 |
| 1.586716242 | 0.787360659 | 0.43107077 | 0.855669112 |
| 0.138345837 | 0.787266796 | 0.431125702 | 0.855669112 |
| 1.124972483 | 0.787246158 | 0.431137781 | 0.855669112 |
| 0.255259245 | 0.787223993 | 0.431150754 | 0.855669112 |
| 1.068727409 | -0.787130179 | 0.431205665 | 0.855669112 |
| 1.033826463 | -0.787084853 | 0.431232196 | 0.855669112 |
| 0.369445282 | -0.787071816 | 0.431239827 | 0.855669112 |
| 0.101403384 | 0.787054255 | 0.431250106 | 0.855669112 |
| 1.06008875 | -0.787014391 | 0.431273442 | 0.855669112 |
| 0.389280429 | -0.786996688 | 0.431283805 | 0.855669112 |
| 1.539829995 | 0.786985808 | 0.431290174 | 0.855669112 |
| 0.665854542 | 0.786983835 | 0.431291329 | 0.855669112 |
| 0.227047649 | 0.786980118 | 0.431293505 | 0.855669112 |
| 0.53706329 | 0.786971702 | 0.431298431 | 0.855669112 |
| 0.105056692 | -0.786949601 | 0.43131137 | 0.855669112 |
| 0.78289257 | 0.786921 | 0.431328114 | 0.855669112 |
| 0.22712117 | -0.78683785 | 0.431376794 | 0.85572393 |
| 1.294656108 | 0.786666082 | 0.431477364 | 0.855831045 |
| 2.571143454 | 0.786612029 | 0.431509015 | 0.855831045 |
| 1.123030064 | -0.786610913 | 0.431509669 | 0.855831045 |
| 0.167211624 | 0.786601828 | 0.431514989 | 0.855831045 |
| 1.544119339 | 0.786410719 | 0.431626906 | 0.855985563 |
| 1.994502215 | 0.786349395 | 0.431662822 | 0.855985563 |
| 0.322576887 | 0.786323884 | 0.431677763 | 0.855985563 |
| 0.587364641 | 0.78630938 | 0.431686258 | 0.855985563 |
| 0.40359158 | 0.786276812 | 0.431705334 | 0.855985563 |
| 0.299967106 | 0.786226048 | 0.431735068 | 0.855985563 |
| 0.281986643 | -0.786217166 | 0.431740271 | 0.855985563 |
| 1.54385838 | 0.786081148 | 0.431819948 | 0.856101786 |
| 0.26336467 | 0.786012098 | 0.431860399 | 0.856140237 |
| 0.390499195 | 0.785859849 | 0.431949599 | 0.85621474 |
| 0.481482867 | 0.785843057 | 0.431959438 | 0.85621474 |
| 0.399925016 | 0.785823737 | 0.431970758 | 0.85621474 |
| 0.174322185 | -0.785789491 | 0.431990824 | 0.85621474 |
| 0.759938237 | -0.785768241 | 0.432003276 | 0.85621474 |
| 1.045525274 | -0.785704826 | 0.432040435 | 0.85624665 |
| 0.18335188 | 0.785665616 | 0.432063412 | 0.856250449 |
| 3.232664713 | 0.785527273 | 0.432144486 | 0.856258097 |
| 1.499958148 | -0.785442911 | 0.43219393 | 0.856258097 |

| | | | |
|---|---|---|---|
| 0.701605679 | 0.785441456 | 0.432194782 | 0.856258097 |
| 0.332330443 | 0.785430699 | 0.432201088 | 0.856258097 |
| 0.499077223 | 0.785398386 | 0.432220027 | 0.856258097 |
| 0.283974895 | 0.785395462 | 0.432221741 | 0.856258097 |
| 0.320538711 | -0.785344056 | 0.432251872 | 0.856258097 |
| 0.416759457 | -0.785338488 | 0.432255135 | 0.856258097 |
| 1.096065158 | -0.785320759 | 0.432265528 | 0.856258097 |
| 0.274523795 | 0.7852997 | 0.432277872 | 0.856258097 |
| 0.636477771 | 0.785218581 | 0.432325423 | 0.856292539 |
| 0.303930661 | -0.785152169 | 0.432364355 | 0.856292539 |
| 0.281596168 | -0.785143756 | 0.432369288 | 0.856292539 |
| 0.372399234 | -0.785126331 | 0.432379503 | 0.856292539 |
| 0.337815633 | -0.785054043 | 0.432421883 | 0.856308362 |
| 1.558911658 | 0.784994781 | 0.432456629 | 0.856308362 |
| 2.032705608 | -0.784990783 | 0.432458973 | 0.856308362 |
| 0.282719244 | -0.784969012 | 0.432471738 | 0.856308362 |
| 0.57671238 | 0.78481511 | 0.432561979 | 0.856349977 |
| 0.177610972 | -0.784790032 | 0.432576685 | 0.856349977 |
| 0.383647195 | -0.784745028 | 0.432603077 | 0.856349977 |
| 0.085571424 | 0.784742713 | 0.432604434 | 0.856349977 |
| 0.508128562 | 0.784707622 | 0.432625013 | 0.856349977 |
| 0.15622815 | 0.784689917 | 0.432635396 | 0.856349977 |
| 2.566087454 | 0.784670609 | 0.432646719 | 0.856349977 |
| 2.599922023 | -0.784645827 | 0.432661253 | 0.856349977 |
| 1.077697419 | -0.78439341 | 0.432809304 | 0.856576914 |
| 1.462259403 | 0.784378507 | 0.432818046 | 0.856576914 |
| 0.265986084 | -0.784289997 | 0.432869968 | 0.856601429 |
| 2.046904355 | -0.784278847 | 0.432876508 | 0.856601429 |
| 1.098825718 | -0.784237961 | 0.432900494 | 0.856601429 |
| 0.512325112 | 0.784189511 | 0.432928919 | 0.856601429 |
| 0.510351537 | -0.784177824 | 0.432935776 | 0.856601429 |
| 0.082738072 | -0.784087542 | 0.432988745 | 0.856664545 |
| 0.095391267 | -0.783935003 | 0.43307825 | 0.856785172 |
| 0.163671312 | 0.783881793 | 0.433109474 | 0.856785172 |
| 0.649891518 | -0.783875898 | 0.433112933 | 0.856785172 |
| 0.327994178 | -0.783802309 | 0.433156119 | 0.856794405 |
| 2.61497194 | -0.783681795 | 0.433226847 | 0.856794405 |
| 0.772369739 | 0.783612258 | 0.433267661 | 0.856794405 |
| 2.08131715 | -0.783582265 | 0.433285265 | 0.856794405 |
| 0.154174699 | -0.783582075 | 0.433285377 | 0.856794405 |
| 0.176975367 | -0.783573089 | 0.433290651 | 0.856794405 |
| 0.317940371 | 0.783514841 | 0.433324842 | 0.856794405 |
| 2.046840055 | -0.783507682 | 0.433329044 | 0.856794405 |
| 0.361070901 | -0.783487665 | 0.433340794 | 0.856794405 |
| 1.066799223 | 0.78348291 | 0.433343586 | 0.856794405 |

| | | | |
|---|---|---|---|
| 0.500155142 | 0.783472995 | 0.433349406 | 0.856794405 |
| 0.135667766 | -0.783386435 | 0.433400219 | 0.856853203 |
| 0.320798348 | -0.783316539 | 0.433441253 | 0.856892662 |
| 0.17846773 | 0.783186634 | 0.433517522 | 0.857001771 |
| 0.326899486 | -0.783108569 | 0.433563359 | 0.857050713 |
| 0.401626154 | -0.783002601 | 0.433625585 | 0.857132045 |
| 3.234892418 | 0.78294578 | 0.433658953 | 0.85713521 |
| 0.845133436 | 0.782928076 | 0.433669349 | 0.85713521 |
| 0.125227171 | -0.782824804 | 0.43373 | 0.857151382 |
| 0.271451001 | 0.782790122 | 0.433750369 | 0.857151382 |
| 0.313580748 | -0.782781513 | 0.433755425 | 0.857151382 |
| 0.243321019 | -0.782739172 | 0.433780294 | 0.857151382 |
| 0.394512388 | -0.782734665 | 0.433782941 | 0.857151382 |
| 0.157536649 | 0.782661944 | 0.433825655 | 0.857162926 |
| 0.566094184 | 0.782652933 | 0.433830948 | 0.857162926 |
| 0.353182021 | -0.782581664 | 0.433872812 | 0.857203985 |
| 3.237119574 | -0.782507559 | 0.433916345 | 0.857248335 |
| 0.434840276 | 0.78247103 | 0.433937804 | 0.857249076 |
| 0.158095101 | -0.782428807 | 0.43396261 | 0.857256427 |
| 2.06116819 | 0.782267126 | 0.434057602 | 0.857342599 |
| 1.248597529 | -0.782193272 | 0.434100998 | 0.857342599 |
| 0.162745474 | 0.782177819 | 0.434110078 | 0.857342599 |
| 0.096411023 | -0.782156413 | 0.434122656 | 0.857342599 |
| 0.50949754 | -0.782129114 | 0.434138698 | 0.857342599 |
| 0.669613882 | -0.782118145 | 0.434145144 | 0.857342599 |
| 1.670297356 | -0.782094339 | 0.434159133 | 0.857342599 |
| 0.219884921 | -0.782013115 | 0.434206866 | 0.857342599 |
| 1.601854684 | 0.781976356 | 0.434228469 | 0.857342599 |
| 0.589890646 | 0.78196555 | 0.43423482 | 0.857342599 |
| 0.206986414 | -0.781902618 | 0.434271806 | 0.857342599 |
| 0.261890679 | 0.781859945 | 0.434296887 | 0.857342599 |
| 0.202784282 | 0.781835792 | 0.434311084 | 0.857342599 |
| 0.072485471 | 0.781825848 | 0.434316928 | 0.857342599 |
| 0.099789524 | -0.781796139 | 0.43433439 | 0.857342599 |
| 0.1404634 | -0.781772357 | 0.434348369 | 0.857342599 |
| 1.554150517 | -0.781744565 | 0.434364705 | 0.857342599 |
| 0.16388913 | 0.781660452 | 0.434414149 | 0.857376178 |
| 0.324322626 | 0.781643877 | 0.434423893 | 0.857376178 |
| 0.40910491 | 0.78156262 | 0.434471662 | 0.857418884 |
| 0.352171655 | -0.781535325 | 0.434487709 | 0.857418884 |
| 3.236173739 | 0.781429764 | 0.434549771 | 0.857465253 |
| 0.41718602 | 0.781370061 | 0.434584874 | 0.857465253 |
| 1.473956143 | 0.781293299 | 0.43463001 | 0.857465253 |
| 0.354616003 | 0.78127671 | 0.434639765 | 0.857465253 |
| 0.297686024 | -0.781269007 | 0.434644295 | 0.857465253 |

| | | | |
|---|---|---|---|
| 1.160559051 | -0.781260138 | 0.43464951 | 0.857465253 |
| 1.60556766 | 0.781244282 | 0.434658834 | 0.857465253 |
| 2.022275509 | -0.78115931 | 0.434708802 | 0.85751847 |
| 0.269362483 | 0.781126679 | 0.434727992 | 0.85751847 |
| 0.672946623 | -0.780839783 | 0.434896732 | 0.857809699 |
| 3.23498188 | -0.780756566 | 0.434945684 | 0.857812603 |
| 0.288477397 | 0.780745824 | 0.434952003 | 0.857812603 |
| 2.088907545 | -0.780722225 | 0.434965886 | 0.857812603 |
| 0.18504324 | 0.780693818 | 0.434982597 | 0.857812603 |
| 0.272920384 | 0.780632525 | 0.435018657 | 0.857842106 |
| 1.182966563 | 0.780464995 | 0.435117224 | 0.857919903 |
| 1.182966563 | 0.780464995 | 0.435117224 | 0.857919903 |
| 0.730191814 | -0.780457879 | 0.435121411 | 0.857919903 |
| 0.361930076 | -0.780365484 | 0.435175778 | 0.857985491 |
| 1.223917902 | -0.780306174 | 0.43521068 | 0.858010568 |
| 1.484691703 | -0.780200429 | 0.43527291 | 0.858010568 |
| 1.484691703 | -0.780200429 | 0.43527291 | 0.858010568 |
| 1.484691703 | -0.780200429 | 0.43527291 | 0.858010568 |
| 0.662118833 | -0.779965225 | 0.435411344 | 0.85824184 |
| 0.477549596 | -0.779843013 | 0.435483285 | 0.858336744 |
| 2.584465067 | -0.779811708 | 0.435501714 | 0.858336744 |
| 1.493488084 | -0.779770076 | 0.435526223 | 0.858343441 |
| 0.229304796 | 0.779673046 | 0.435583348 | 0.858414414 |
| 1.614317825 | -0.779553996 | 0.435653443 | 0.858475033 |
| 2.69279323 | -0.779549082 | 0.435656337 | 0.858475033 |
| 2.012115774 | -0.77927747 | 0.435816284 | 0.858707083 |
| 0.60015419 | -0.779277378 | 0.435816338 | 0.858707083 |
| 1.083970732 | 0.779162865 | 0.435883782 | 0.858761064 |
| 0.2510247 | 0.779159138 | 0.435885978 | 0.858761064 |
| 1.209969098 | -0.77901956 | 0.435968192 | 0.858879878 |
| 3.237561896 | 0.778970386 | 0.435997159 | 0.858879878 |
| 0.242731298 | -0.778949169 | 0.436009658 | 0.858879878 |
| 0.400466814 | -0.778857045 | 0.43606393 | 0.85894517 |
| 1.024583453 | 0.778707746 | 0.436151892 | 0.859044335 |
| 2.670804453 | 0.778699875 | 0.43615653 | 0.859044335 |
| 1.545299757 | 0.778449379 | 0.436304138 | 0.859106176 |
| 0.34857773 | -0.778445598 | 0.436306366 | 0.859106176 |
| 0.190092922 | 0.778260006 | 0.436415748 | 0.859106176 |
| 2.078220527 | 0.778228912 | 0.436434075 | 0.859106176 |
| 2.036895794 | -0.77821457 | 0.436442529 | 0.859106176 |
| 0.754263933 | -0.77817073 | 0.43646837 | 0.859106176 |
| 3.231347203 | -0.778169636 | 0.436469015 | 0.859106176 |
| 0.705964517 | -0.778165404 | 0.436471509 | 0.859106176 |
| 0.212273837 | 0.778163233 | 0.436472789 | 0.859106176 |
| 0.529387541 | 0.778098467 | 0.436510966 | 0.859106176 |

| | | | |
|---|---|---|---|
| 0.367417257 | 0.77802627 | 0.436553527 | 0.859106176 |
| 0.216836955 | 0.778012896 | 0.436561411 | 0.859106176 |
| 0.548160898 | 0.77796728 | 0.436588303 | 0.859106176 |
| 2.586934186 | 0.777956253 | 0.436594804 | 0.859106176 |
| 0.684191913 | -0.777949359 | 0.436598868 | 0.859106176 |
| 0.471160871 | 0.777911417 | 0.436621237 | 0.859106176 |
| 0.117926204 | -0.777905035 | 0.436625 | 0.859106176 |
| 2.583932991 | 0.777848376 | 0.436658405 | 0.859106176 |
| 3.24292335 | 0.777841321 | 0.436662564 | 0.859106176 |
| 3.240890871 | 0.777750389 | 0.43671618 | 0.859106176 |
| 2.578516194 | -0.777744116 | 0.436719879 | 0.859106176 |
| 0.363543782 | -0.777738361 | 0.436723273 | 0.859106176 |
| 2.048939461 | 0.777736342 | 0.436724463 | 0.859106176 |
| 0.757539777 | -0.77773434 | 0.436725643 | 0.859106176 |
| 1.121484201 | -0.777697914 | 0.436747122 | 0.859106176 |
| 0.375022044 | 0.777689229 | 0.436752244 | 0.859106176 |
| 1.100769863 | -0.77767872 | 0.43675844 | 0.859106176 |
| 0.610037464 | -0.777566611 | 0.436824551 | 0.859145881 |
| 1.215613029 | -0.777509298 | 0.436858351 | 0.859145881 |
| 0.548313997 | -0.777480246 | 0.436875485 | 0.859145881 |
| 0.744505685 | 0.777457476 | 0.436888913 | 0.859145881 |
| 0.645776806 | -0.777426061 | 0.436907442 | 0.859145881 |
| 0.308487228 | 0.777362217 | 0.436945097 | 0.859145881 |
| 0.225467536 | 0.777292834 | 0.436986022 | 0.859145881 |
| 0.264003677 | -0.777289448 | 0.436988019 | 0.859145881 |
| 0.332268194 | -0.777202935 | 0.437039051 | 0.859145881 |
| 3.238491799 | -0.777181429 | 0.437051737 | 0.859145881 |
| 2.012075564 | -0.777145663 | 0.437072836 | 0.859145881 |
| 0.162793989 | -0.777077302 | 0.437113164 | 0.859145881 |
| 2.614678169 | 0.777069154 | 0.437117971 | 0.859145881 |
| 0.155749889 | 0.777048567 | 0.437130117 | 0.859145881 |
| 0.44124127 | 0.777045017 | 0.437132211 | 0.859145881 |
| 0.661845907 | -0.777034088 | 0.437138659 | 0.859145881 |
| 0.250724658 | -0.777000189 | 0.437158659 | 0.859145881 |
| 0.585503209 | 0.776999637 | 0.437158984 | 0.859145881 |
| 1.114488207 | -0.77694982 | 0.437188377 | 0.859162116 |
| 0.43897243 | 0.776694332 | 0.437339132 | 0.859404047 |
| 0.565972745 | 0.776669545 | 0.437353759 | 0.859404047 |
| 0.382376695 | 0.776576224 | 0.437408834 | 0.85947073 |
| 0.273857287 | 0.776480457 | 0.437465355 | 0.859540251 |
| 0.18131441 | -0.776443371 | 0.437487245 | 0.859541722 |
| 2.583576862 | -0.776282146 | 0.437582413 | 0.859687158 |
| 0.375536088 | -0.776082152 | 0.437700481 | 0.859749141 |
| 0.504243828 | 0.776062851 | 0.437711877 | 0.859749141 |
| 3.241161853 | -0.776045959 | 0.43772185 | 0.859749141 |

| | | | |
|---|---|---|---|
| 0.128566315 | -0.77602088 | 0.437736658 | 0.859749141 |
| 0.40292232 | -0.775969389 | 0.43776706 | 0.859749141 |
| 1.092561066 | -0.775940003 | 0.437784412 | 0.859749141 |
| 0.66373618 | 0.775919066 | 0.437796775 | 0.859749141 |
| 1.590996239 | 0.775914702 | 0.437799351 | 0.859749141 |
| 2.042505536 | 0.775906364 | 0.437804275 | 0.859749141 |
| 0.169372034 | -0.775828999 | 0.437849959 | 0.859797327 |
| 0.291006796 | 0.775721464 | 0.437913464 | 0.859834977 |
| 3.232504752 | 0.775707001 | 0.437922005 | 0.859834977 |
| 3.245469599 | -0.775609179 | 0.437979779 | 0.859834977 |
| 0.230064898 | -0.775580153 | 0.437996923 | 0.859834977 |
| 0.450531356 | -0.775543324 | 0.438018675 | 0.859834977 |
| 3.232096256 | -0.775539834 | 0.438020737 | 0.859834977 |
| 1.111837475 | 0.775523631 | 0.438030308 | 0.859834977 |
| 0.096219353 | -0.775461215 | 0.438067175 | 0.859834977 |
| 2.06602397 | -0.775457505 | 0.438069367 | 0.859834977 |
| 0.401778211 | 0.775438466 | 0.438080613 | 0.859834977 |
| 1.626425166 | -0.775345228 | 0.438135691 | 0.85990157 |
| 2.030391291 | 0.775263873 | 0.438183752 | 0.859954385 |
| 0.596502096 | -0.775202648 | 0.438219923 | 0.859979478 |
| 2.57036698 | -0.775170629 | 0.438238841 | 0.859979478 |
| 0.622725602 | 0.775054357 | 0.43830754 | 0.860038012 |
| 2.569893187 | 0.775048136 | 0.438311217 | 0.860038012 |
| 1.285475987 | 0.775012745 | 0.438332129 | 0.860038012 |
| 0.154257019 | 0.774907648 | 0.438394232 | 0.860118356 |
| 0.415425793 | 0.77486486 | 0.438419518 | 0.860126461 |
| 1.020300778 | 0.774661778 | 0.438539542 | 0.860300415 |
| 2.057569341 | -0.774643231 | 0.438550504 | 0.860300415 |
| 0.535232172 | -0.774514485 | 0.438626606 | 0.860349091 |
| 0.6774955 | 0.774497385 | 0.438636714 | 0.860349091 |
| 1.597740433 | -0.774493857 | 0.4386388 | 0.860349091 |
| 0.168023454 | -0.774361321 | 0.43871715 | 0.860423861 |
| 0.532236064 | 0.774351946 | 0.438722692 | 0.860423861 |
| 0.583709021 | -0.774321982 | 0.438740407 | 0.860423861 |
| 0.381581413 | -0.774218312 | 0.438801701 | 0.860474877 |
| 0.156025163 | -0.774194074 | 0.438816032 | 0.860474877 |
| 1.018817245 | 0.774155822 | 0.43883865 | 0.860474877 |
| 1.562876808 | 0.774065842 | 0.438891856 | 0.860474877 |
| 0.093059203 | -0.774018536 | 0.43891983 | 0.860474877 |
| 0.21422489 | -0.773986198 | 0.438938953 | 0.860474877 |
| 0.563512497 | 0.773961002 | 0.438953853 | 0.860474877 |
| 0.500244085 | 0.77395032 | 0.43896017 | 0.860474877 |
| 0.095291581 | -0.773935951 | 0.438968668 | 0.860474877 |
| 1.898832716 | 0.773920073 | 0.438978058 | 0.860474877 |
| 0.112888331 | -0.773853017 | 0.439017716 | 0.860503392 |

| | | | |
|---|---|---|---|
| 0.294509087 | -0.773823904 | 0.439034934 | 0.860503392 |
| 0.221851955 | 0.773684911 | 0.439117145 | 0.860541524 |
| 2.028907752 | -0.773667116 | 0.439127671 | 0.860541524 |
| 1.25021626 | -0.773657301 | 0.439133477 | 0.860541524 |
| 0.305955766 | 0.773647877 | 0.439139051 | 0.860541524 |
| 0.188571984 | 0.773544534 | 0.439200183 | 0.860549901 |
| 0.121104188 | -0.773538722 | 0.439203622 | 0.860549901 |
| 0.224351157 | -0.773533311 | 0.439206823 | 0.860549901 |
| 1.171093924 | 0.773438725 | 0.439262779 | 0.860618064 |
| 0.476812162 | 0.773382409 | 0.439296098 | 0.86064187 |
| 0.075136542 | 0.77320142 | 0.439403186 | 0.860778909 |
| 0.684773135 | -0.773192628 | 0.439408388 | 0.860778909 |
| 0.270767078 | 0.773128105 | 0.43944657 | 0.860812229 |
| 0.22959684 | -0.772990008 | 0.439528294 | 0.860930837 |
| 1.764871728 | 0.772724677 | 0.439685339 | 0.861068312 |
| 0.62299873 | -0.772700135 | 0.439699867 | 0.861068312 |
| 0.445087356 | 0.772694093 | 0.439703443 | 0.861068312 |
| 0.371258744 | 0.772678603 | 0.439712613 | 0.861068312 |
| 0.544922546 | 0.772658399 | 0.439724573 | 0.861068312 |
| 2.050897228 | 0.772602005 | 0.439757958 | 0.861068312 |
| 1.021965338 | -0.772592289 | 0.439763709 | 0.861068312 |
| 0.347681017 | -0.772585201 | 0.439767905 | 0.861068312 |
| 0.318080328 | 0.772548872 | 0.439789413 | 0.861068957 |
| 0.292493859 | 0.772425357 | 0.43986254 | 0.861170663 |
| 3.235312084 | 0.772318355 | 0.439925897 | 0.861189481 |
| 0.104735824 | 0.772298638 | 0.439937572 | 0.861189481 |
| 0.219255489 | -0.772293324 | 0.439940719 | 0.861189481 |
| 0.453279406 | -0.772241827 | 0.439971213 | 0.861189481 |
| 0.107991196 | -0.772208958 | 0.439990677 | 0.861189481 |
| 0.314990081 | -0.772104016 | 0.440052824 | 0.861189481 |
| 0.425634038 | -0.772051434 | 0.440083965 | 0.861189481 |
| 0.425634038 | -0.772051434 | 0.440083965 | 0.861189481 |
| 0.425634038 | -0.772051434 | 0.440083965 | 0.861189481 |
| 0.425634038 | -0.772051434 | 0.440083965 | 0.861189481 |
| 0.411880188 | -0.771919804 | 0.440161927 | 0.861259244 |
| 0.26516498 | 0.771919713 | 0.440161981 | 0.861259244 |
| 0.103476854 | -0.771836414 | 0.440211321 | 0.861298366 |
| 0.367760982 | 0.771813332 | 0.440224994 | 0.861298366 |
| 0.279094895 | 0.771778669 | 0.440245527 | 0.861298366 |
| 1.01100986 | -0.771657659 | 0.440317214 | 0.861375725 |
| 1.235094471 | 0.771631825 | 0.440332519 | 0.861375725 |
| 0.151167044 | -0.771604639 | 0.440348626 | 0.861375725 |
| 2.084303621 | -0.771552821 | 0.440379327 | 0.861394336 |
| 0.375858721 | 0.771441284 | 0.440445412 | 0.861482156 |
| 0.528082455 | -0.771352185 | 0.440498208 | 0.861495171 |

| | | | |
|---|---|---|---|
| 0.393860071 | 0.771312685 | 0.440521615 | 0.861495171 |
| 0.202676394 | 0.771305819 | 0.440525684 | 0.861495171 |
| 0.341760538 | 0.771287025 | 0.440536822 | 0.861495171 |
| 0.099748112 | -0.771160596 | 0.440611747 | 0.861595314 |
| 0.822846878 | -0.7711291 | 0.440630414 | 0.861595314 |
| 3.246726729 | 0.77107112 | 0.440664778 | 0.86162107 |
| 3.231793139 | 0.770980187 | 0.440718675 | 0.861685016 |
| 0.483387915 | -0.770867555 | 0.44078544 | 0.861749718 |
| 0.191975938 | -0.77083501 | 0.440804733 | 0.861749718 |
| 2.001135596 | 0.770817094 | 0.440815353 | 0.861749718 |
| 0.594637905 | -0.770752661 | 0.440853552 | 0.86175797 |
| 0.343095729 | 0.770731803 | 0.440865917 | 0.86175797 |
| 2.538021539 | 0.770665244 | 0.440905378 | 0.86175797 |
| 0.457180601 | -0.770639838 | 0.440920441 | 0.86175797 |
| 1.420073787 | -0.770553366 | 0.440971712 | 0.86175797 |
| 0.064139944 | 0.770537133 | 0.440981337 | 0.86175797 |
| 1.43552053 | -0.770461328 | 0.441026286 | 0.86175797 |
| 0.404387476 | -0.770457778 | 0.441028391 | 0.86175797 |
| 0.523754125 | -0.770442661 | 0.441037355 | 0.86175797 |
| 0.285345853 | -0.770400288 | 0.441062483 | 0.86175797 |
| 1.534482969 | -0.770380611 | 0.441074151 | 0.86175797 |
| 0.246617701 | 0.770348406 | 0.44109325 | 0.86175797 |
| 3.235743429 | 0.770345263 | 0.441095113 | 0.86175797 |
| 1.348924543 | -0.770257289 | 0.441147287 | 0.861818488 |
| 0.117605026 | 0.770190373 | 0.441186974 | 0.86185461 |
| 0.227168534 | 0.770153565 | 0.441208805 | 0.861855847 |
| 0.669198898 | -0.769955413 | 0.441326342 | 0.862044026 |
| 0.681401296 | -0.76989999 | 0.44135922 | 0.86205229 |
| 1.535809466 | -0.7698768 | 0.441372977 | 0.86205229 |
| 0.69112259 | 0.769715715 | 0.441468546 | 0.862082664 |
| 1.639303436 | -0.76971258 | 0.441470406 | 0.862082664 |
| 0.158522496 | 0.76970895 | 0.44147256 | 0.862082664 |
| 0.415965963 | -0.769707632 | 0.441473342 | 0.862082664 |
| 3.236327521 | -0.769582761 | 0.441547434 | 0.862185937 |
| 0.098842813 | -0.769520253 | 0.441584526 | 0.862214137 |
| 0.719409897 | 0.76948695 | 0.441604289 | 0.862214137 |
| 1.197257004 | -0.76939051 | 0.441661521 | 0.862284471 |
| 0.319100568 | 0.769182866 | 0.44178476 | 0.862411995 |
| 1.17761268 | -0.769175603 | 0.441789072 | 0.862411995 |
| 0.139414523 | -0.769173243 | 0.441790473 | 0.862411995 |
| 0.407314032 | 0.769000733 | 0.441892876 | 0.862453494 |
| 0.200434878 | -0.768995902 | 0.441895743 | 0.862453494 |
| 0.207914012 | -0.768986598 | 0.441901267 | 0.862453494 |
| 0.073175402 | 0.768971691 | 0.441910116 | 0.862453494 |
| 0.575701715 | 0.768941921 | 0.44192779 | 0.862453494 |

| | | | |
|---|---|---|---|
| 0.398129995 | 0.768923028 | 0.441939006 | 0.862453494 |
| 0.213113418 | -0.768731398 | 0.442052782 | 0.862634125 |
| 0.187596666 | 0.768536931 | 0.442168259 | 0.862796178 |
| 0.353761043 | 0.768486112 | 0.442198439 | 0.862796178 |
| 0.656025302 | -0.768484346 | 0.442199487 | 0.862796178 |
| 0.269110071 | -0.768414148 | 0.442241177 | 0.862836114 |
| 0.479388909 | 0.768370225 | 0.442267264 | 0.862845606 |
| 0.306005949 | -0.768296671 | 0.442310952 | 0.862889434 |
| 0.124127585 | -0.768252885 | 0.44233696 | 0.862897016 |
| 0.585445127 | 0.768218667 | 0.442357285 | 0.862897016 |
| 0.519217515 | 0.768123478 | 0.44241383 | 0.862951373 |
| 0.94789515 | -0.768100298 | 0.4424276 | 0.862951373 |
| 0.12704703 | -0.767941427 | 0.442521984 | 0.862971363 |
| 1.549967511 | -0.767926272 | 0.442530988 | 0.862971363 |
| 1.176893948 | 0.767911544 | 0.442539738 | 0.862971363 |
| 0.724848196 | -0.767906648 | 0.442542647 | 0.862971363 |
| 0.218498104 | -0.767871732 | 0.442563393 | 0.862971363 |
| 0.241469874 | -0.767865742 | 0.442566952 | 0.862971363 |
| 0.134972531 | -0.767832969 | 0.442586425 | 0.862971363 |
| 0.500876824 | -0.767743381 | 0.442639658 | 0.863018674 |
| 0.149282604 | 0.76772069 | 0.442653142 | 0.863018674 |
| 0.974584927 | -0.767647414 | 0.442696686 | 0.863062184 |
| 0.610100003 | 0.767589106 | 0.442731336 | 0.863076344 |
| 0.128299564 | -0.767532823 | 0.442764786 | 0.863076344 |
| 1.486557868 | -0.767503876 | 0.442781989 | 0.863076344 |
| 0.528398536 | -0.767492316 | 0.44278886 | 0.863076344 |
| 0.59821785 | 0.767423654 | 0.442829669 | 0.863090365 |
| 0.297330518 | -0.767408782 | 0.442838509 | 0.863090365 |
| 0.167192485 | -0.76730282 | 0.442901492 | 0.863171742 |
| 0.526037094 | -0.76719089 | 0.442968029 | 0.863260035 |
| 0.329788132 | 0.767086852 | 0.443029878 | 0.863296827 |
| 0.281136801 | 0.767067719 | 0.443041254 | 0.863296827 |
| 1.238879523 | -0.767044128 | 0.443055279 | 0.863296827 |
| 0.355331649 | 0.767012644 | 0.443073998 | 0.863296827 |
| 0.789202054 | 0.76698056 | 0.443093074 | 0.863296827 |
| 2.572130208 | -0.766856142 | 0.443167052 | 0.863384642 |
| 0.544606563 | 0.766833332 | 0.443180616 | 0.863384642 |
| 0.075239954 | -0.766755813 | 0.443226713 | 0.863396599 |
| 0.183019127 | -0.766751589 | 0.443229224 | 0.863396599 |
| 0.267827047 | -0.766666633 | 0.443279747 | 0.863453646 |
| 1.522999677 | 0.76661656 | 0.443309526 | 0.863466705 |
| 0.639507958 | -0.766583942 | 0.443328926 | 0.863466705 |
| 0.27299331 | 0.766526506 | 0.443363087 | 0.863491875 |
| 0.44824992 | -0.766468922 | 0.443397337 | 0.863517216 |
| 0.567460873 | 0.766416673 | 0.443428415 | 0.863536378 |

| | | | |
| --- | --- | --- | --- |
| 0.553422765 | 0.76620505 | 0.443554304 | 0.863658011 |
| 0.286809446 | 0.766184867 | 0.443566311 | 0.863658011 |
| 0.730244401 | 0.766155504 | 0.443583781 | 0.863658011 |
| 0.478978069 | -0.766122905 | 0.443603175 | 0.863658011 |
| 0.403977682 | -0.766041832 | 0.443651412 | 0.863658011 |
| 2.616479259 | -0.766016759 | 0.44366633 | 0.863658011 |
| 0.221691066 | 0.766005688 | 0.443672918 | 0.863658011 |
| 0.366150097 | -0.765954439 | 0.443703412 | 0.863658011 |
| 0.370025778 | -0.765928331 | 0.443718948 | 0.863658011 |
| 2.588687652 | 0.76588286 | 0.443746005 | 0.863658011 |
| 0.119000132 | 0.765830971 | 0.443776884 | 0.863658011 |
| 0.953523799 | 0.765783876 | 0.44380491 | 0.863658011 |
| 0.125028771 | -0.765753735 | 0.443822847 | 0.863658011 |
| 0.569021589 | 0.765663574 | 0.443876506 | 0.863658011 |
| 3.230727085 | -0.765661021 | 0.443878026 | 0.863658011 |
| 0.676883734 | 0.765504367 | 0.443971267 | 0.863658011 |
| 0.232514579 | -0.765486408 | 0.443981957 | 0.863658011 |
| 0.147536277 | 0.765484922 | 0.443982842 | 0.863658011 |
| 1.477691529 | 0.765464912 | 0.443994753 | 0.863658011 |
| 0.236250559 | -0.765437982 | 0.444010783 | 0.863658011 |
| 0.715310199 | -0.765435752 | 0.44401211 | 0.863658011 |
| 2.097318573 | -0.765425646 | 0.444018126 | 0.863658011 |
| 1.533707539 | -0.765404947 | 0.444030448 | 0.863658011 |
| 0.458022507 | 0.765366283 | 0.444053465 | 0.863658011 |
| 0.612371153 | 0.765362636 | 0.444055636 | 0.863658011 |
| 0.126132188 | 0.765357691 | 0.444058579 | 0.863658011 |
| 0.687449375 | 0.765314724 | 0.444084159 | 0.863658011 |
| 1.27458144 | -0.765225756 | 0.444137125 | 0.863658011 |
| 1.44508608 | -0.76518862 | 0.444159235 | 0.863658011 |
| 0.109018554 | -0.765163504 | 0.444174189 | 0.863658011 |
| 0.239638903 | -0.765134628 | 0.444191382 | 0.863658011 |
| 2.056164223 | -0.765098439 | 0.44421293 | 0.863658011 |
| 0.279982211 | -0.76509778 | 0.444213322 | 0.863658011 |
| 0.718190807 | -0.765085841 | 0.44422043 | 0.863658011 |
| 0.225426117 | -0.765062473 | 0.444234345 | 0.863658011 |
| 3.234759759 | 0.764934898 | 0.444310312 | 0.863745429 |
| 0.423845121 | -0.764901377 | 0.444330274 | 0.863745429 |
| 0.96956803 | -0.764867656 | 0.444350356 | 0.863745429 |
| 2.109803805 | -0.764844265 | 0.444364286 | 0.863745429 |
| 0.758618313 | 0.764709459 | 0.444444573 | 0.863860189 |
| 0.120755923 | -0.764652246 | 0.444478649 | 0.863885125 |
| 0.69592471 | 0.764580683 | 0.444521275 | 0.863926673 |
| 3.22941992 | 0.764442529 | 0.444603573 | 0.864007687 |
| 1.997031133 | -0.764432505 | 0.444609544 | 0.864007687 |
| 0.153778035 | 0.764337468 | 0.444666163 | 0.864007687 |

| | | | |
|---|---|---|---|
| 0.728298831 | 0.764333961 | 0.444668252 | 0.864007687 |
| 0.982665543 | 0.764332349 | 0.444669213 | 0.864007687 |
| 0.136710036 | 0.76424214 | 0.444722959 | 0.864029129 |
| 0.915545044 | -0.764199855 | 0.444748153 | 0.864029129 |
| 1.992200825 | 0.764160623 | 0.444771529 | 0.864029129 |
| 2.542463717 | 0.764147147 | 0.444779559 | 0.864029129 |
| 0.368334756 | -0.764085147 | 0.444816503 | 0.864029129 |
| 0.599441303 | 0.76407212 | 0.444824266 | 0.864029129 |
| 0.226594969 | -0.764008003 | 0.444862473 | 0.864029129 |
| 1.226925745 | 0.764003574 | 0.444865113 | 0.864029129 |
| 0.344185048 | -0.763967185 | 0.444886798 | 0.864029129 |
| 0.297590876 | 0.763926097 | 0.444911285 | 0.864029129 |
| 0.215218194 | -0.763921523 | 0.44491401 | 0.864029129 |
| 1.170572783 | 0.763803687 | 0.444984239 | 0.864124239 |
| 0.176930837 | -0.763722275 | 0.445032763 | 0.864159781 |
| 0.463198721 | 0.763701662 | 0.44504505 | 0.864159781 |
| 1.055072672 | -0.76355457 | 0.445132731 | 0.864280051 |
| 0.11338306 | -0.763477347 | 0.445178767 | 0.864280051 |
| 0.140885245 | 0.763454658 | 0.445192293 | 0.864280051 |
| 0.33487403 | 0.763425865 | 0.445209459 | 0.864280051 |
| 0.294421602 | -0.763419463 | 0.445213276 | 0.864280051 |
| 0.143091876 | -0.763351456 | 0.445253822 | 0.864288563 |
| 0.163097097 | -0.7633408 | 0.445260176 | 0.864288563 |
| 1.025860363 | -0.763297199 | 0.445286172 | 0.86429776 |
| 0.099597972 | 0.763200464 | 0.445343852 | 0.864368452 |
| 0.337938388 | 0.763021776 | 0.445450409 | 0.864379745 |
| 0.291943063 | -0.762999236 | 0.445463852 | 0.864379745 |
| 0.487741716 | 0.762998849 | 0.445464082 | 0.864379745 |
| 0.862723779 | 0.762974838 | 0.445478402 | 0.864379745 |
| 0.376694725 | -0.762944844 | 0.445496291 | 0.864379745 |
| 1.027365231 | 0.76293082 | 0.445504655 | 0.864379745 |
| 0.306276899 | -0.762895341 | 0.445525815 | 0.864379745 |
| 0.728641902 | 0.762880193 | 0.44553485 | 0.864379745 |
| 0.145839416 | -0.76284566 | 0.445555447 | 0.864379745 |
| 0.200056786 | 0.762827252 | 0.445566426 | 0.864379745 |
| 1.072041192 | 0.762791868 | 0.445587532 | 0.864379745 |
| 2.058583461 | -0.762730341 | 0.445624232 | 0.864379745 |
| 0.639047778 | -0.762727298 | 0.445626047 | 0.864379745 |
| 0.323384152 | -0.76262499 | 0.445687077 | 0.864380992 |
| 3.233166575 | 0.762620914 | 0.445689508 | 0.864380992 |
| 0.543275246 | 0.762612441 | 0.445694563 | 0.864380992 |
| 0.314196107 | -0.762553366 | 0.445729805 | 0.864380992 |
| 2.068395404 | 0.762535694 | 0.445740348 | 0.864380992 |
| 0.973574808 | -0.762512394 | 0.445754249 | 0.864380992 |
| 3.242542963 | 0.762300491 | 0.445880681 | 0.864560167 |

| | | | |
|---|---|---|---|
| 0.108038409 | -0.7622843 | 0.445890342 | 0.864560167 |
| 1.561041552 | -0.762250618 | 0.445910441 | 0.864560167 |
| 0.108717106 | 0.762113611 | 0.4459922 | 0.864641696 |
| 0.264638465 | -0.762078896 | 0.446012917 | 0.864641696 |
| 0.615188326 | 0.762073246 | 0.446016289 | 0.864641696 |
| 0.515460312 | -0.762006195 | 0.446056307 | 0.864654598 |
| 0.250264776 | 0.761990829 | 0.446065478 | 0.864654598 |
| 0.40271187 | 0.761882229 | 0.446130297 | 0.86473814 |
| 1.079620784 | -0.761841378 | 0.446154681 | 0.86473814 |
| 0.432500562 | 0.761799582 | 0.44617963 | 0.86473814 |
| 2.040636551 | 0.761776094 | 0.44619365 | 0.86473814 |
| 0.590230716 | -0.761620812 | 0.44628635 | 0.864854549 |
| 0.568838177 | 0.761581037 | 0.446310096 | 0.864854549 |
| 0.096211654 | -0.761568585 | 0.44631753 | 0.864854549 |
| 0.762913414 | 0.761475744 | 0.446372961 | 0.864872819 |
| 0.137112806 | -0.761472349 | 0.446374989 | 0.864872819 |
| 0.576880523 | 0.761445911 | 0.446390774 | 0.864872819 |
| 0.16042545 | -0.761359286 | 0.446442498 | 0.864931816 |
| 0.127778175 | 0.761291636 | 0.446482895 | 0.864968864 |
| 3.237439299 | -0.761179673 | 0.446549758 | 0.865057178 |
| 0.206029786 | 0.761083387 | 0.446607263 | 0.8651096 |
| 0.175362572 | -0.761063109 | 0.446619374 | 0.8651096 |
| 1.0472276 | 0.760947612 | 0.446688359 | 0.865202005 |
| 0.926050263 | 0.760851932 | 0.446745512 | 0.865271485 |
| 0.28800846 | 0.760764397 | 0.446797803 | 0.865322942 |
| 1.06906871 | -0.760706419 | 0.44683244 | 0.865322942 |
| 0.44142194 | 0.76070058 | 0.446835928 | 0.865322942 |
| 0.491885025 | 0.760615048 | 0.446887029 | 0.865374846 |
| 0.095345118 | 0.760545992 | 0.446928289 | 0.865374846 |
| 0.648283018 | -0.760506322 | 0.446951992 | 0.865374846 |
| 1.693822618 | -0.760504878 | 0.446952854 | 0.865374846 |
| 0.396328339 | -0.760477603 | 0.446969152 | 0.865374846 |
| 2.610706065 | 0.76018486 | 0.447144093 | 0.865672327 |
| 0.672722789 | -0.760130598 | 0.447176525 | 0.865693893 |
| 0.411428309 | -0.760028089 | 0.447237795 | 0.865716436 |
| 0.21017612 | -0.760004442 | 0.44725193 | 0.865716436 |
| 2.631739201 | -0.760004245 | 0.447252047 | 0.865716436 |
| 3.245558635 | 0.759786487 | 0.447382222 | 0.865927181 |
| 0.950503471 | 0.759700958 | 0.447433356 | 0.865929802 |
| 2.065756209 | -0.759685596 | 0.447442541 | 0.865929802 |
| 0.53771445 | -0.759661309 | 0.447457061 | 0.865929802 |
| 0.382365402 | -0.759521769 | 0.447540497 | 0.865929802 |
| 0.146922265 | 0.759520139 | 0.447541472 | 0.865929802 |
| 0.402379186 | -0.759510568 | 0.447547195 | 0.865929802 |
| 0.402379186 | -0.759510568 | 0.447547195 | 0.865929802 |

| | | | |
|---|---|---|---|
| 0.225407263 | -0.759499256 | 0.447553959 | 0.865929802 |
| 0.476947195 | -0.759341226 | 0.447648462 | 0.86603869 |
| 0.372701625 | -0.759333908 | 0.447652839 | 0.86603869 |
| 0.575955994 | -0.759266519 | 0.447693142 | 0.866069278 |
| 0.378300196 | 0.759185313 | 0.44774171 | 0.866069278 |
| 0.161185246 | 0.759163086 | 0.447755005 | 0.866069278 |
| 0.228328787 | 0.759132712 | 0.447773172 | 0.866069278 |
| 1.544100725 | -0.759074241 | 0.447808147 | 0.866069278 |
| 0.668632629 | 0.759059059 | 0.447817229 | 0.866069278 |
| 0.213642169 | -0.759037301 | 0.447830244 | 0.866069278 |
| 0.95768726 | -0.758914074 | 0.447903959 | 0.866069278 |
| 0.220681255 | 0.758873934 | 0.447927973 | 0.866069278 |
| 0.315791702 | -0.758866211 | 0.447932593 | 0.866069278 |
| 3.230297345 | -0.758842861 | 0.447946563 | 0.866069278 |
| 1.249903924 | 0.758838158 | 0.447949377 | 0.866069278 |
| 0.13961934 | 0.758810773 | 0.44796576 | 0.866069278 |
| 0.308197387 | -0.758808922 | 0.447966868 | 0.866069278 |
| 2.688445079 | 0.758750419 | 0.44800187 | 0.866093855 |
| 0.649374454 | 0.758703241 | 0.448030098 | 0.866093855 |
| 0.686228459 | 0.758668554 | 0.448050853 | 0.866093855 |
| 2.615613384 | -0.758645265 | 0.448064788 | 0.866093855 |
| 3.232576231 | -0.758578446 | 0.44810477 | 0.866104162 |
| 0.384403817 | -0.758565153 | 0.448112725 | 0.866104162 |
| 2.537631148 | -0.758506242 | 0.448147977 | 0.866131124 |
| 0.380131864 | 0.758455357 | 0.448178429 | 0.866148806 |
| 2.150708884 | -0.758316778 | 0.448261365 | 0.866183352 |
| 2.677651335 | 0.758268337 | 0.448290358 | 0.866183352 |
| 0.309287832 | 0.758263667 | 0.448293154 | 0.866183352 |
| 1.715356179 | 0.75820918 | 0.448325766 | 0.866183352 |
| 0.528031988 | 0.758194968 | 0.448334273 | 0.866183352 |
| 1.167110996 | 0.75809589 | 0.44839358 | 0.866183352 |
| 0.530931303 | 0.758026773 | 0.448434955 | 0.866183352 |
| 0.375057655 | -0.758024645 | 0.448436229 | 0.866183352 |
| 0.123037825 | 0.758010841 | 0.448444493 | 0.866183352 |
| 1.062560645 | 0.757950674 | 0.448480512 | 0.866183352 |
| 0.229272328 | 0.757925817 | 0.448495394 | 0.866183352 |
| 0.696474603 | 0.757918359 | 0.448499859 | 0.866183352 |
| 0.330364474 | -0.757864948 | 0.448531836 | 0.866183352 |
| 0.214673836 | -0.7577933 | 0.448574734 | 0.866183352 |
| 0.576257873 | -0.757785654 | 0.448579312 | 0.866183352 |
| 0.291892995 | 0.757748648 | 0.448601469 | 0.866183352 |
| 0.281463084 | -0.757743693 | 0.448604436 | 0.866183352 |
| 0.137059548 | 0.757738278 | 0.448607679 | 0.866183352 |
| 3.23781639 | -0.757690618 | 0.448636217 | 0.866183352 |
| 1.525983143 | -0.757665093 | 0.448651501 | 0.866183352 |

| | | | |
|---|---|---|---|
| 3.233117623 | 0.757646284 | 0.448662764 | 0.866183352 |
| 1.557816574 | 0.757556304 | 0.448716647 | 0.866183352 |
| 0.284777425 | -0.75754035 | 0.448726202 | 0.866183352 |
| 0.198123838 | -0.757506143 | 0.448746687 | 0.866183352 |
| 1.532820417 | 0.757458177 | 0.448775413 | 0.866183352 |
| 2.095865326 | 0.757457856 | 0.448775606 | 0.866183352 |
| 3.253344963 | -0.757454952 | 0.448777344 | 0.866183352 |
| 0.504538094 | 0.757429112 | 0.44879282 | 0.866183352 |
| 0.240285231 | -0.757328708 | 0.448852956 | 0.866258294 |
| 2.611740336 | -0.757280157 | 0.448882036 | 0.866264139 |
| 0.172666495 | 0.757252509 | 0.448898597 | 0.866264139 |
| 0.270993537 | 0.757201257 | 0.448929297 | 0.866268081 |
| 0.34746906 | 0.757177961 | 0.448943252 | 0.866268081 |
| 0.193397044 | -0.757043263 | 0.449023944 | 0.866303369 |
| 3.237704906 | 0.757025182 | 0.449034776 | 0.866303369 |
| 0.647643486 | 0.757022148 | 0.449036594 | 0.866303369 |
| 0.148239777 | -0.757005165 | 0.449046768 | 0.866303369 |
| 0.180227156 | -0.756839741 | 0.449145881 | 0.866432925 |
| 1.56360606 | -0.756759929 | 0.449193703 | 0.866432925 |
| 1.070575333 | 0.756753598 | 0.449197497 | 0.866432925 |
| 0.175367328 | 0.756750815 | 0.449199165 | 0.866432925 |
| 0.343947339 | -0.756650078 | 0.449259531 | 0.866481169 |
| 0.281807681 | 0.756637949 | 0.449266799 | 0.866481169 |
| 0.752065814 | 0.7563979 | 0.449410666 | 0.86668014 |
| 0.175371354 | -0.756394679 | 0.449412597 | 0.86668014 |
| 0.466986592 | 0.75629841 | 0.449470301 | 0.866750309 |
| 0.23063296 | -0.756257399 | 0.449494885 | 0.866756605 |
| 3.250981645 | 0.756165436 | 0.449550013 | 0.866821798 |
| 0.255986987 | -0.756046322 | 0.449621423 | 0.866833971 |
| 2.036205444 | -0.756045277 | 0.44962205 | 0.866833971 |
| 1.035824853 | -0.756043483 | 0.449623125 | 0.866833971 |
| 0.224356152 | 0.755999076 | 0.44964975 | 0.866833971 |
| 2.630283757 | -0.755977098 | 0.449662927 | 0.866833971 |
| 0.405302159 | 0.755881855 | 0.449720034 | 0.866891686 |
| 0.227167519 | 0.755856047 | 0.449735509 | 0.866891686 |
| 0.18630491 | 0.755707744 | 0.44982444 | 0.866920906 |
| 2.022717501 | 0.755693913 | 0.449832735 | 0.866920906 |
| 0.207549361 | -0.75567775 | 0.449842427 | 0.866920906 |
| 0.218983462 | 0.755660585 | 0.449852721 | 0.866920906 |
| 0.273397574 | 0.755606118 | 0.449885387 | 0.866920906 |
| 0.526086506 | 0.75557114 | 0.449906365 | 0.866920906 |
| 0.123120679 | -0.755518779 | 0.449937769 | 0.866920906 |
| 0.761152868 | -0.755512019 | 0.449941823 | 0.866920906 |
| 0.244538188 | 0.755501288 | 0.44994826 | 0.866920906 |
| 1.997698712 | 0.755475227 | 0.449963891 | 0.866920906 |

| | | | |
|---|---|---|---|
| 0.240192091 | -0.755351843 | 0.4500379 | 0.867006136 |
| 0.7027181 | 0.755330376 | 0.450050777 | 0.867006136 |
| 0.613378728 | -0.755206129 | 0.450125312 | 0.867108638 |
| 0.216678017 | -0.755141584 | 0.450164035 | 0.867142148 |
| 0.795291062 | 0.755074671 | 0.45020418 | 0.867178395 |
| 0.224166935 | 0.754947644 | 0.450280397 | 0.867284115 |
| 0.378881019 | 0.75483535 | 0.450347781 | 0.867344983 |
| 0.232864879 | 0.754793468 | 0.450372913 | 0.867344983 |
| 0.184319738 | -0.75478833 | 0.450375997 | 0.867344983 |
| 0.675583548 | 0.754715213 | 0.450419876 | 0.867367903 |
| 1.530418908 | -0.754697403 | 0.450430565 | 0.867367903 |
| 0.243203882 | -0.754618009 | 0.450478215 | 0.867379601 |
| 2.06287792 | -0.754589417 | 0.450495375 | 0.867379601 |
| 0.152902196 | -0.754579579 | 0.45050128 | 0.867379601 |
| 1.532478415 | -0.754545102 | 0.450521974 | 0.867379601 |
| 0.451969561 | -0.754369226 | 0.450627545 | 0.867541773 |
| 1.588786169 | -0.754321495 | 0.450656199 | 0.867555858 |
| 0.532195105 | 0.754201813 | 0.450728049 | 0.867653096 |
| 1.066734822 | -0.754113565 | 0.450781033 | 0.867707856 |
| 3.23627014 | -0.754037607 | 0.450826641 | 0.867707856 |
| 0.58965544 | 0.75387999 | 0.450921287 | 0.867707856 |
| 1.629950763 | 0.753866241 | 0.450929544 | 0.867707856 |
| 2.554174115 | -0.753855469 | 0.450936012 | 0.867707856 |
| 0.652153464 | -0.753846862 | 0.450941181 | 0.867707856 |
| 0.735936356 | -0.753845981 | 0.450941711 | 0.867707856 |
| 1.039862585 | -0.75379902 | 0.450969913 | 0.867707856 |
| 1.039862585 | -0.75379902 | 0.450969913 | 0.867707856 |
| 1.039862585 | -0.75379902 | 0.450969913 | 0.867707856 |
| 0.369518678 | -0.753729794 | 0.451011488 | 0.867746785 |
| 0.449826369 | -0.753655281 | 0.451056241 | 0.867783587 |
| 0.109052756 | -0.753626874 | 0.451073302 | 0.867783587 |
| 0.407693519 | -0.753328929 | 0.451252279 | 0.868024118 |
| 2.129469703 | 0.753312023 | 0.451262436 | 0.868024118 |
| 0.156880262 | -0.753285683 | 0.45127826 | 0.868024118 |
| 0.535044995 | 0.753276583 | 0.451283728 | 0.868024118 |
| 1.144332152 | 0.753196121 | 0.45133207 | 0.868076034 |
| 1.115464398 | 0.753122977 | 0.451376018 | 0.868119496 |
| 2.686427076 | 0.753062994 | 0.451412061 | 0.868124368 |
| 0.708666496 | 0.752996285 | 0.451452147 | 0.868124368 |
| 2.084918913 | -0.752941819 | 0.451484877 | 0.868124368 |
| 0.273514354 | -0.752939348 | 0.451486362 | 0.868124368 |
| 0.25773503 | -0.752933166 | 0.451490077 | 0.868124368 |
| 0.214903043 | 0.752905567 | 0.451506662 | 0.868124368 |
| 0.214837893 | -0.75278184 | 0.451581021 | 0.868169583 |
| 3.229745082 | -0.752759252 | 0.451594597 | 0.868169583 |

| | | | |
|---|---|---|---|
| 0.378214236 | -0.752732356 | 0.451610762 | 0.868169583 |
| 0.377105554 | 0.752723035 | 0.451616365 | 0.868169583 |
| 1.694052 | -0.752684013 | 0.451639819 | 0.868169583 |
| 0.251619232 | -0.752628705 | 0.451673063 | 0.868169583 |
| 0.634019194 | 0.752533505 | 0.451730289 | 0.868169583 |
| 1.086889192 | -0.752531478 | 0.451731507 | 0.868169583 |
| 0.197125117 | -0.752481508 | 0.451761546 | 0.868169583 |
| 0.652282717 | -0.752435412 | 0.451789258 | 0.868169583 |
| 0.245531354 | 0.752404158 | 0.451808047 | 0.868169583 |
| 0.978690359 | -0.752397964 | 0.451811771 | 0.868169583 |
| 2.601234596 | -0.75233804 | 0.451847797 | 0.868169583 |
| 2.609285528 | 0.752280364 | 0.451882474 | 0.868169583 |
| 2.090496142 | 0.752237213 | 0.451908418 | 0.868169583 |
| 0.213453337 | -0.752186279 | 0.451939044 | 0.868169583 |
| 3.238100887 | 0.752183207 | 0.451940891 | 0.868169583 |
| 0.801234971 | 0.752101925 | 0.451989766 | 0.868169583 |
| 0.45374267 | -0.75202667 | 0.45203502 | 0.868169583 |
| 0.722724066 | -0.751988719 | 0.452057843 | 0.868169583 |
| 0.0864087 | -0.751967695 | 0.452070486 | 0.868169583 |
| 2.053174142 | 0.751927095 | 0.452094903 | 0.868169583 |
| 0.592007839 | -0.751903319 | 0.452109202 | 0.868169583 |
| 0.082027523 | -0.751891174 | 0.452116506 | 0.868169583 |
| 0.722717575 | -0.751884047 | 0.452120793 | 0.868169583 |
| 1.613921648 | -0.751880101 | 0.452123166 | 0.868169583 |
| 0.162550388 | -0.751808845 | 0.452166022 | 0.868169583 |
| 0.659346186 | 0.751763463 | 0.452193318 | 0.868169583 |
| 0.098505061 | 0.751746183 | 0.452203712 | 0.868169583 |
| 0.596856549 | -0.751715061 | 0.452222431 | 0.868169583 |
| 1.236663273 | 0.751714586 | 0.452222717 | 0.868169583 |
| 0.153520444 | -0.751701104 | 0.452230826 | 0.868169583 |
| 1.152892605 | 0.75160321 | 0.452289712 | 0.868169583 |
| 0.08663205 | -0.751602969 | 0.452289857 | 0.868169583 |
| 3.230510475 | -0.751586701 | 0.452299644 | 0.868169583 |
| 1.329303648 | 0.75151697 | 0.452341592 | 0.868169583 |
| 1.329303648 | 0.75151697 | 0.452341592 | 0.868169583 |
| 1.329303648 | 0.75151697 | 0.452341592 | 0.868169583 |
| 3.22832553 | -0.75135362 | 0.452439868 | 0.868317212 |
| 0.674410098 | -0.751276796 | 0.452486091 | 0.868333287 |
| 0.134591278 | -0.751253401 | 0.452500168 | 0.868333287 |
| 0.978940846 | 0.751233214 | 0.452512314 | 0.868333287 |
| 1.12999776 | 0.751123331 | 0.452578436 | 0.868419182 |
| 2.025658925 | 0.750791775 | 0.45277798 | 0.86870599 |
| 0.385640511 | 0.750780363 | 0.452784849 | 0.86870599 |
| 0.092663129 | -0.750768475 | 0.452792005 | 0.86870599 |
| 0.377120803 | 0.750546617 | 0.452925559 | 0.868916248 |

| | | | |
|---|---|---|---|
| 1.174647266 | 0.750504794 | 0.452950738 | 0.868916248 |
| 0.318700008 | 0.75046273 | 0.452976063 | 0.868916248 |
| 1.535677133 | 0.750429488 | 0.452996077 | 0.868916248 |
| 3.231683193 | -0.750351761 | 0.453042876 | 0.868916248 |
| 0.137393697 | -0.750301556 | 0.453073106 | 0.868916248 |
| 0.56595044 | 0.750289478 | 0.453080378 | 0.868916248 |
| 0.553605537 | 0.750262395 | 0.453096686 | 0.868916248 |
| 0.308600647 | -0.750226861 | 0.453118083 | 0.868916248 |
| 2.547510483 | 0.750209933 | 0.453128278 | 0.868916248 |
| 0.343601593 | 0.750195976 | 0.453136682 | 0.868916248 |
| 0.277421092 | -0.749944843 | 0.453287925 | 0.869165274 |
| 0.198791316 | 0.74985988 | 0.4533391 | 0.869189916 |
| 1.638435478 | 0.749846557 | 0.453347125 | 0.869189916 |
| 0.527603078 | 0.749804132 | 0.45337268 | 0.869189916 |
| 0.186657269 | 0.749749928 | 0.453405331 | 0.869189916 |
| 0.113549312 | -0.74974605 | 0.453407667 | 0.869189916 |
| 0.157062802 | -0.74966331 | 0.45345751 | 0.869207627 |
| 0.24336654 | 0.749659737 | 0.453459663 | 0.869207627 |
| 1.598822021 | 0.749488319 | 0.453562936 | 0.869364598 |
| 0.464161912 | 0.749401541 | 0.453615222 | 0.86942178 |
| 0.390474161 | -0.749367828 | 0.453635536 | 0.86942178 |
| 0.26435249 | 0.749301679 | 0.453675396 | 0.869457188 |
| 0.533159725 | 0.749258085 | 0.453701666 | 0.869458005 |
| 1.548925905 | 0.749226745 | 0.453720552 | 0.869458005 |
| 0.503716192 | 0.74919109 | 0.453742039 | 0.869458005 |
| 0.495332938 | -0.749154462 | 0.453764112 | 0.869458005 |
| 0.663872783 | 0.749117912 | 0.45378614 | 0.869458005 |
| 0.702878827 | 0.749088061 | 0.45380413 | 0.869458005 |
| 0.208603677 | -0.749025805 | 0.453841652 | 0.869488922 |
| 0.122153592 | 0.748985565 | 0.453865906 | 0.869494416 |
| 1.195488504 | 0.74889357 | 0.453921356 | 0.869534383 |
| 0.427281106 | -0.748872627 | 0.45393398 | 0.869534383 |
| 1.703285825 | -0.748844512 | 0.453950928 | 0.869534383 |
| 0.669630252 | -0.74879793 | 0.453979008 | 0.869547204 |
| 1.031923992 | -0.74856207 | 0.454121201 | 0.869778584 |
| 2.326630839 | 0.748522048 | 0.454145331 | 0.869783828 |
| 0.220448286 | 0.748438612 | 0.45419564 | 0.869839205 |
| 0.841621999 | 0.748225974 | 0.454323866 | 0.870022001 |
| 0.415162064 | 0.748205597 | 0.454336155 | 0.870022001 |
| 2.606163116 | 0.748163624 | 0.454361469 | 0.870022001 |
| 1.210739299 | -0.748068113 | 0.454419074 | 0.870022001 |
| 2.102710443 | 0.748012066 | 0.454452879 | 0.870022001 |
| 1.157479809 | -0.748010475 | 0.454453839 | 0.870022001 |
| 0.195784044 | -0.747998657 | 0.454460968 | 0.870022001 |
| 0.744996464 | 0.747963295 | 0.454482298 | 0.870022001 |

| | | | |
|---|---|---|---|
| 1.069519468 | -0.74796101 | 0.454483676 | 0.870022001 |
| 2.648988698 | 0.747924495 | 0.454505702 | 0.870023202 |
| 0.188863369 | 0.747841952 | 0.454555494 | 0.870077552 |
| 0.334206341 | -0.747778441 | 0.454593808 | 0.870085879 |
| 2.620002959 | 0.747685148 | 0.454650092 | 0.870085879 |
| 0.226212448 | -0.747678909 | 0.454653856 | 0.870085879 |
| 1.994259307 | 0.747669812 | 0.454659344 | 0.870085879 |
| 2.146284723 | 0.74765738 | 0.454666845 | 0.870085879 |
| 0.27938717 | -0.747584932 | 0.454710556 | 0.870128574 |
| 0.145227395 | -0.74754658 | 0.454733697 | 0.870131902 |
| 0.308575839 | 0.747499255 | 0.454762253 | 0.870145591 |
| 1.611565489 | -0.747343035 | 0.454856522 | 0.870205738 |
| 0.346277036 | -0.747309966 | 0.454876478 | 0.870205738 |
| 1.62015394 | 0.747309914 | 0.45487651 | 0.870205738 |
| 0.515744268 | -0.747271958 | 0.454899416 | 0.870205738 |
| 0.669984788 | -0.747269827 | 0.454900702 | 0.870205738 |
| 0.664180507 | 0.747220231 | 0.454930634 | 0.870222052 |
| 1.309859205 | 0.747145586 | 0.454975686 | 0.87023303 |
| 0.61322684 | -0.747102366 | 0.455001772 | 0.87023303 |
| 0.111144619 | -0.747057647 | 0.455028764 | 0.87023303 |
| 1.057318945 | -0.747053962 | 0.455030989 | 0.87023303 |
| 1.16901501 | -0.747033414 | 0.455043392 | 0.87023303 |
| 0.684049189 | -0.746974255 | 0.455079101 | 0.870260388 |
| 0.660249418 | 0.746927795 | 0.455107147 | 0.8702607 |
| 1.516312536 | -0.746903069 | 0.455122073 | 0.8702607 |
| 0.080293465 | -0.746801401 | 0.45518345 | 0.870297664 |
| 0.161971301 | 0.746793922 | 0.455187965 | 0.870297664 |
| 0.594889272 | 0.746764678 | 0.455205621 | 0.870297664 |
| 0.191993558 | 0.746682219 | 0.455255405 | 0.870351919 |
| 0.282813453 | 0.746543269 | 0.455339304 | 0.870449782 |
| 1.611986317 | -0.746526528 | 0.455349413 | 0.870449782 |
| 0.139817509 | 0.746421334 | 0.455412936 | 0.870502042 |
| 0.809962517 | -0.746410346 | 0.455419571 | 0.870502042 |
| 0.39329798 | 0.746372617 | 0.455442356 | 0.870504669 |
| 0.542222084 | -0.746273529 | 0.455502199 | 0.870578122 |
| 0.114832978 | -0.746203463 | 0.455544516 | 0.870618076 |
| 0.398533169 | -0.746108969 | 0.455601592 | 0.870671022 |
| 0.626723124 | 0.746084066 | 0.455616634 | 0.870671022 |
| 0.599075453 | 0.74596524 | 0.455688413 | 0.870671022 |
| 0.363445901 | 0.745957196 | 0.455693272 | 0.870671022 |
| 0.39161224 | 0.745950987 | 0.455697023 | 0.870671022 |
| 3.234318968 | -0.745944889 | 0.455700707 | 0.870671022 |
| 0.231885271 | -0.745853493 | 0.455755922 | 0.870735599 |
| 0.151161047 | -0.745769673 | 0.455806563 | 0.870750334 |
| 2.583786469 | 0.745659607 | 0.455873066 | 0.870750334 |

| | | | |
|---|---|---|---|
| 0.279188179 | -0.745588014 | 0.455916326 | 0.870750334 |
| 1.238385356 | -0.745549813 | 0.455939409 | 0.870750334 |
| 2.128278907 | 0.745534881 | 0.455948433 | 0.870750334 |
| 0.299437417 | 0.745494828 | 0.455972637 | 0.870750334 |
| 0.558432347 | 0.745361197 | 0.456053395 | 0.870750334 |
| 0.194463529 | 0.745348922 | 0.456060813 | 0.870750334 |
| 2.60210441 | -0.745302092 | 0.456089117 | 0.870750334 |
| 0.709382125 | 0.745289345 | 0.456096821 | 0.870750334 |
| 2.028575561 | -0.745232034 | 0.456131461 | 0.870750334 |
| 0.212794821 | -0.745183371 | 0.456160874 | 0.870750334 |
| 0.442525139 | -0.74513704 | 0.456188879 | 0.870750334 |
| 2.137121934 | 0.74510005 | 0.456211239 | 0.870750334 |
| 0.222557296 | -0.745099921 | 0.456211317 | 0.870750334 |
| 0.059081824 | -0.745096815 | 0.456213194 | 0.870750334 |
| 0.426125051 | 0.745090882 | 0.456216781 | 0.870750334 |
| 1.209855354 | 0.745090009 | 0.456217309 | 0.870750334 |
| 1.300774122 | -0.745083987 | 0.456220949 | 0.870750334 |
| 0.141187132 | -0.745079642 | 0.456223576 | 0.870750334 |
| 0.048585564 | 0.745033672 | 0.456251364 | 0.870750334 |
| 1.065960063 | 0.744991989 | 0.456276563 | 0.870750334 |
| 0.653284948 | 0.74498927 | 0.456278207 | 0.870750334 |
| 1.110758308 | -0.744980302 | 0.456283628 | 0.870750334 |
| 1.570591237 | -0.744954798 | 0.456299046 | 0.870750334 |
| 0.226987951 | 0.744851466 | 0.456361518 | 0.870828677 |
| 2.036971541 | -0.744717945 | 0.456442249 | 0.870924032 |
| 0.488637444 | 0.744664325 | 0.456474671 | 0.870924032 |
| 1.498564199 | -0.744637444 | 0.456490926 | 0.870924032 |
| 2.08116511 | 0.744607076 | 0.456509289 | 0.870924032 |
| 1.620066903 | -0.74459169 | 0.456518593 | 0.870924032 |
| 0.173060562 | 0.744525897 | 0.45655838 | 0.870959068 |
| 1.085328775 | -0.744296151 | 0.456697329 | 0.87116415 |
| 2.648057866 | 0.744276072 | 0.456709474 | 0.87116415 |
| 0.595535627 | -0.744224897 | 0.456740428 | 0.87116415 |
| 0.203979742 | 0.744181353 | 0.456766767 | 0.87116415 |
| 0.217702652 | 0.744151509 | 0.45678482 | 0.87116415 |
| 1.101014625 | 0.744121836 | 0.45680277 | 0.87116415 |
| 0.11436762 | -0.744066752 | 0.456836093 | 0.87116415 |
| 1.641347841 | -0.74406476 | 0.456837297 | 0.87116415 |
| 0.200141421 | -0.743928999 | 0.456919431 | 0.871213596 |
| 0.269682735 | -0.743862702 | 0.456959542 | 0.871213596 |
| 0.119599931 | -0.74383377 | 0.456977047 | 0.871213596 |
| 0.712408498 | 0.743804979 | 0.456994467 | 0.871213596 |
| 0.420090213 | -0.743766309 | 0.457017866 | 0.871213596 |
| 0.397333713 | -0.743719915 | 0.457045939 | 0.871213596 |
| 0.128505341 | -0.743698377 | 0.457058972 | 0.871213596 |

| | | | |
|---|---|---|---|
| 0.089214048 | 0.743682557 | 0.457068545 | 0.871213596 |
| 1.206043962 | -0.743657945 | 0.457083438 | 0.871213596 |
| 0.279730811 | -0.743645812 | 0.45709078 | 0.871213596 |
| 1.018790276 | -0.743632339 | 0.457098933 | 0.871213596 |
| 0.485456967 | -0.743572132 | 0.457135368 | 0.871214127 |
| 0.200250199 | 0.743561061 | 0.457142068 | 0.871214127 |
| 0.310651826 | 0.743438656 | 0.457216148 | 0.871314467 |
| 0.133965569 | 0.743399012 | 0.457240142 | 0.871319352 |
| 0.660624422 | -0.743354132 | 0.457267306 | 0.871330278 |
| 2.101912797 | -0.74327896 | 0.457312807 | 0.871361709 |
| 0.202769626 | 0.743256067 | 0.457326664 | 0.871361709 |
| 0.112044903 | 0.743185246 | 0.457369535 | 0.871402556 |
| 1.168643308 | 0.743044226 | 0.457454905 | 0.871424924 |
| 3.233283279 | -0.743034035 | 0.457461075 | 0.871424924 |
| 3.216449646 | 0.742996393 | 0.457483864 | 0.871424924 |
| 0.945642182 | -0.742977451 | 0.457495332 | 0.871424924 |
| 0.212760053 | -0.742974082 | 0.457497372 | 0.871424924 |
| 0.323957828 | -0.742953434 | 0.457509874 | 0.871424924 |
| 0.410873611 | -0.742895346 | 0.457545043 | 0.871451088 |
| 0.093885783 | -0.742789575 | 0.457609088 | 0.871501325 |
| 0.066958842 | -0.742780985 | 0.45761429 | 0.871501325 |
| 3.2363018 | 0.742738275 | 0.457640152 | 0.871509757 |
| 0.224676446 | -0.742642044 | 0.457698426 | 0.871579908 |
| 0.369068512 | 0.742559604 | 0.457748353 | 0.871629585 |
| 0.705794383 | 0.742514997 | 0.457775369 | 0.871629585 |
| 0.171571454 | -0.742492775 | 0.457788828 | 0.871629585 |
| 0.132042736 | 0.742362407 | 0.45786779 | 0.871736918 |
| 1.104652901 | 0.742299335 | 0.457905995 | 0.871736918 |
| 2.678990978 | -0.742293511 | 0.457909522 | 0.871736918 |
| 1.170716149 | -0.742180104 | 0.457978222 | 0.871821525 |
| 0.147872318 | -0.742116885 | 0.458016521 | 0.871821525 |
| 0.447535988 | -0.74208417 | 0.45803634 | 0.871821525 |
| 0.900228695 | 0.742078565 | 0.458039736 | 0.871821525 |
| 1.542832446 | 0.741966523 | 0.458107619 | 0.871879863 |
| 0.285584427 | 0.741957189 | 0.458113274 | 0.871879863 |
| 0.150720755 | -0.74179565 | 0.458211157 | 0.87197914 |
| 1.566244461 | -0.741785841 | 0.458217101 | 0.87197914 |
| 0.269708296 | -0.741764921 | 0.458229778 | 0.87197914 |
| 1.675285014 | -0.741724358 | 0.458254359 | 0.871985104 |
| 0.17770236 | -0.741644057 | 0.458303023 | 0.872036891 |
| 2.010065943 | 0.741574716 | 0.458345047 | 0.872066321 |
| 0.273944837 | 0.741547756 | 0.458361387 | 0.872066321 |
| 0.142851692 | 0.741508001 | 0.458385483 | 0.872071356 |
| 0.467944905 | -0.741433569 | 0.458430597 | 0.872116377 |
| 0.211720571 | -0.741325745 | 0.458495955 | 0.872170309 |

| | | | |
|---|---|---|---|
| 1.546858797 | 0.741311936 | 0.458504326 | 0.872170309 |
| 0.519704258 | -0.741280636 | 0.4585233 | 0.872170309 |
| 0.268056658 | -0.741161894 | 0.458595285 | 0.87224068 |
| 1.10117373 | -0.741148834 | 0.458603203 | 0.87224068 |
| 1.056683215 | -0.741064348 | 0.458654425 | 0.872270176 |
| 0.772569839 | 0.741052483 | 0.458661619 | 0.872270176 |
| 0.224866683 | -0.740974112 | 0.458709137 | 0.872281344 |
| 1.25090999 | -0.74097203 | 0.458710399 | 0.872281344 |
| 0.476854624 | 0.740824659 | 0.458799762 | 0.872312792 |
| 0.17003462 | 0.740819102 | 0.458803131 | 0.872312792 |
| 0.708150193 | 0.740808215 | 0.458809734 | 0.872312792 |
| 1.050974028 | -0.740803229 | 0.458812757 | 0.872312792 |
| 0.128274959 | -0.74046049 | 0.459020627 | 0.872667196 |
| 0.585502577 | 0.74039681 | 0.459059254 | 0.872699825 |
| 1.411504395 | 0.74030239 | 0.459116531 | 0.872738191 |
| 0.679093508 | -0.740264961 | 0.459139237 | 0.872738191 |
| 0.367518442 | -0.740257388 | 0.459143832 | 0.872738191 |
| 2.071161699 | -0.74015036 | 0.459208764 | 0.87280194 |
| 0.203876254 | -0.740101332 | 0.459238511 | 0.87280194 |
| 0.137891928 | -0.740072395 | 0.459256068 | 0.87280194 |
| 0.187761089 | -0.740060579 | 0.459263237 | 0.87280194 |
| 0.177172711 | -0.739932287 | 0.459341082 | 0.872909078 |
| 0.135663117 | 0.739892249 | 0.459365378 | 0.872914449 |
| 0.157850277 | -0.739757627 | 0.459447074 | 0.873028014 |
| 0.1951482 | -0.739721226 | 0.459469166 | 0.873028014 |
| 3.232421801 | -0.739687625 | 0.459489558 | 0.873028014 |
| 0.210422955 | 0.73955868 | 0.459567822 | 0.873124392 |
| 2.072262489 | -0.739533288 | 0.459583234 | 0.873124392 |
| 1.125180672 | 0.739431236 | 0.459645181 | 0.873186605 |
| 0.699176787 | -0.739400162 | 0.459664044 | 0.873186605 |
| 0.127521913 | 0.739373203 | 0.45968041 | 0.873186605 |
| 1.161202259 | -0.739148046 | 0.459817105 | 0.873341364 |
| 0.203040372 | 0.739140717 | 0.459821555 | 0.873341364 |
| 0.208161134 | 0.739132866 | 0.459826321 | 0.873341364 |
| 0.482685047 | 0.739078412 | 0.459859385 | 0.873363363 |
| 0.376278678 | -0.739036029 | 0.45988512 | 0.873368671 |
| 0.070284025 | -0.739003056 | 0.459905141 | 0.873368671 |
| 0.726449561 | -0.738868309 | 0.459986968 | 0.873483263 |
| 1.633564525 | -0.738788321 | 0.460035544 | 0.873512428 |
| 0.21070771 | 0.738735256 | 0.460067773 | 0.873512428 |
| 2.606244927 | -0.73871163 | 0.460082122 | 0.873512428 |
| 0.471343861 | 0.738701016 | 0.460088569 | 0.873512428 |
| 0.082459213 | -0.73865971 | 0.460113657 | 0.873512428 |
| 3.237901973 | -0.738613232 | 0.460141887 | 0.873512428 |
| 2.675902458 | 0.738509104 | 0.460205137 | 0.873512428 |

| | | | |
|---|---|---|---|
| 2.624551357 | -0.738488561 | 0.460217616 | 0.873512428 |
| 0.247815982 | -0.738480042 | 0.460222791 | 0.873512428 |
| 0.28344918 | -0.738478011 | 0.460224025 | 0.873512428 |
| 0.154503821 | 0.738453926 | 0.460238655 | 0.873512428 |
| 1.072147225 | 0.738318905 | 0.460320681 | 0.873627328 |
| 1.996247056 | -0.738252056 | 0.460361295 | 0.873634656 |
| 1.56025824 | -0.738204743 | 0.460390041 | 0.873634656 |
| 0.333349293 | -0.738172329 | 0.460409736 | 0.873634656 |
| 0.09962347 | 0.738121155 | 0.460440829 | 0.873634656 |
| 0.373617173 | -0.738119888 | 0.460441599 | 0.873634656 |
| 2.614956927 | 0.738072825 | 0.460470196 | 0.873634656 |
| 1.640950732 | -0.738064996 | 0.460474954 | 0.873634656 |
| 1.101265503 | 0.7379941 | 0.460518034 | 0.873675622 |
| 2.05391697 | 0.737952709 | 0.460543187 | 0.873682573 |
| 0.346018347 | -0.737909962 | 0.460569165 | 0.873691088 |
| 1.111866908 | -0.737807329 | 0.460631539 | 0.873740559 |
| 1.972810126 | 0.737755523 | 0.460663025 | 0.873740559 |
| 1.193711554 | -0.737746815 | 0.460668318 | 0.873740559 |
| 2.607877469 | -0.737706283 | 0.460692953 | 0.873740559 |
| 0.506211526 | 0.737690258 | 0.460702693 | 0.873740559 |
| 1.600193015 | 0.737416691 | 0.460868988 | 0.873977589 |
| 0.558722991 | -0.737413933 | 0.460870665 | 0.873977589 |
| 0.241928941 | -0.737327966 | 0.460922929 | 0.874035934 |
| 0.629694028 | 0.73726713 | 0.460959917 | 0.874050069 |
| 0.374775991 | 0.73724499 | 0.460973379 | 0.874050069 |
| 2.162749826 | 0.737136804 | 0.46103916 | 0.874134031 |
| 3.237082143 | -0.73705512 | 0.46108883 | 0.874149574 |
| 1.601146487 | 0.737031631 | 0.461103114 | 0.874149574 |
| 0.433484573 | -0.737017253 | 0.461111858 | 0.874149574 |
| 0.245186809 | 0.736910305 | 0.461176897 | 0.874232109 |
| 2.094215302 | -0.736823876 | 0.461229462 | 0.874290991 |
| 0.39131667 | 0.736731167 | 0.46128585 | 0.874357113 |
| 2.024940478 | -0.736681506 | 0.461316056 | 0.874364517 |
| 1.091183992 | 0.736654034 | 0.461332767 | 0.874364517 |
| 0.356915423 | 0.736541408 | 0.461401277 | 0.874387369 |
| 0.565865869 | -0.73650635 | 0.461422605 | 0.874387369 |
| 0.609108017 | 0.736498468 | 0.4614274 | 0.874387369 |
| 0.676215512 | -0.73642773 | 0.461470434 | 0.874387369 |
| 1.088706946 | 0.736407633 | 0.461482661 | 0.874387369 |
| 1.148678285 | -0.73639366 | 0.461491162 | 0.874387369 |
| 1.634972461 | -0.736386751 | 0.461495365 | 0.874387369 |
| 0.690477555 | 0.736307788 | 0.461543408 | 0.874401007 |
| 0.770002095 | -0.736263352 | 0.461570445 | 0.874401007 |
| 0.686242592 | 0.736250655 | 0.46157817 | 0.874401007 |
| 0.454308102 | 0.736131607 | 0.461650609 | 0.874401007 |

| | | | |
|---|---|---|---|
| 0.435591064 | -0.736120644 | 0.46165728 | 0.874401007 |
| 0.45074426 | -0.736103147 | 0.461667928 | 0.874401007 |
| 0.656454418 | 0.736051498 | 0.461699358 | 0.874401007 |
| 0.102137303 | -0.736027792 | 0.461713785 | 0.874401007 |
| 0.716389805 | -0.735991968 | 0.461735586 | 0.874401007 |
| 0.155348652 | -0.735966525 | 0.46175107 | 0.874401007 |
| 0.319513289 | 0.735927334 | 0.461774921 | 0.874401007 |
| 0.362287033 | -0.735902307 | 0.461790153 | 0.874401007 |
| 0.481364138 | 0.735832893 | 0.461832401 | 0.874401007 |
| 0.147280047 | 0.735810918 | 0.461845776 | 0.874401007 |
| 2.671767585 | -0.735806483 | 0.461848475 | 0.874401007 |
| 0.301022917 | -0.73579066 | 0.461858106 | 0.874401007 |
| 0.458331129 | -0.73574035 | 0.461888729 | 0.874401007 |
| 2.064606962 | -0.735697994 | 0.461914511 | 0.874401007 |
| 0.286441276 | 0.735696806 | 0.461915234 | 0.874401007 |
| 0.104347983 | -0.735619313 | 0.461962406 | 0.874401007 |
| 1.575519449 | 0.73561741 | 0.461963564 | 0.874401007 |
| 1.022018893 | 0.735564245 | 0.461995929 | 0.874401007 |
| 0.232406714 | -0.735562145 | 0.461997207 | 0.874401007 |
| 1.22458483 | -0.735522399 | 0.462021404 | 0.874401905 |
| 0.541208662 | 0.735490714 | 0.462040694 | 0.874401905 |
| 3.233814296 | 0.735384767 | 0.462105196 | 0.874449218 |
| 0.306378046 | -0.735378997 | 0.462108709 | 0.874449218 |
| 2.693586462 | -0.735266719 | 0.462177073 | 0.87453788 |
| 1.651428654 | 0.735103222 | 0.462276632 | 0.874584485 |
| 0.15226891 | 0.735000072 | 0.46233945 | 0.874584485 |
| 2.069004002 | 0.735000038 | 0.462339471 | 0.874584485 |
| 1.078783293 | -0.734992521 | 0.462344049 | 0.874584485 |
| 0.324398611 | -0.734928224 | 0.462383208 | 0.874584485 |
| 0.670872317 | -0.734830645 | 0.462442641 | 0.874584485 |
| 1.058924285 | -0.734806225 | 0.462457516 | 0.874584485 |
| 3.242694047 | 0.734753541 | 0.462489606 | 0.874584485 |
| 1.575413752 | 0.73474578 | 0.462494334 | 0.874584485 |
| 0.66499438 | -0.734743431 | 0.462495765 | 0.874584485 |
| 0.149789216 | -0.734736805 | 0.462499801 | 0.874584485 |
| 0.214242341 | 0.73470545 | 0.4625189 | 0.874584485 |
| 0.489279466 | -0.734703121 | 0.462520319 | 0.874584485 |
| 1.606137389 | 0.734677708 | 0.4625358 | 0.874584485 |
| 3.237821112 | -0.734645285 | 0.462555551 | 0.874584485 |
| 0.218969967 | -0.73460234 | 0.462581713 | 0.874584485 |
| 1.596901266 | -0.73458059 | 0.462594962 | 0.874584485 |
| 0.378555568 | -0.734551442 | 0.46261272 | 0.874584485 |
| 0.467939713 | -0.7345376 | 0.462621153 | 0.874584485 |
| 0.409830579 | -0.73451993 | 0.462631918 | 0.874584485 |
| 2.07382127 | 0.734416477 | 0.462694948 | 0.874660125 |

| | | | |
|---|---|---|---|
| 0.634359696 | -0.734380379 | 0.462716942 | 0.874660125 |
| 0.279269128 | -0.734348333 | 0.462736467 | 0.874660125 |
| 1.599522747 | -0.734298176 | 0.462767029 | 0.874677229 |
| 0.374682242 | -0.734239566 | 0.462802743 | 0.874704069 |
| 2.70354381 | 0.734183456 | 0.462836935 | 0.87471051 |
| 0.362997324 | -0.734142243 | 0.46286205 | 0.87471051 |
| 0.762977818 | 0.73406038 | 0.462911939 | 0.87471051 |
| 0.373605291 | 0.73404895 | 0.462918905 | 0.87471051 |
| 0.387472445 | -0.733985744 | 0.462957427 | 0.87471051 |
| 0.145975709 | 0.733934769 | 0.462988495 | 0.87471051 |
| 0.200994535 | -0.733928198 | 0.462992501 | 0.87471051 |
| 0.161897902 | -0.733926131 | 0.46299376 | 0.87471051 |
| 0.079307839 | -0.733916261 | 0.462999776 | 0.87471051 |
| 0.661539519 | -0.733836517 | 0.463048381 | 0.87476046 |
| 0.371323193 | 0.733744532 | 0.463104452 | 0.87476046 |
| 0.347624119 | 0.733735031 | 0.463110244 | 0.87476046 |
| 0.507875951 | 0.733731698 | 0.463112276 | 0.87476046 |
| 0.248886324 | -0.73364243 | 0.463166694 | 0.874822607 |
| 0.783037574 | 0.733330128 | 0.463357104 | 0.875110157 |
| 0.179933627 | 0.733300337 | 0.463375269 | 0.875110157 |
| 0.230788772 | -0.733239647 | 0.463412278 | 0.875110157 |
| 0.473374016 | -0.733226036 | 0.463420578 | 0.875110157 |
| 1.149704307 | -0.733216238 | 0.463426553 | 0.875110157 |
| 0.569397977 | 0.73307367 | 0.463513498 | 0.875213251 |
| 1.198127339 | 0.733055463 | 0.463524602 | 0.875213251 |
| 0.11427722 | 0.732974483 | 0.463573993 | 0.875213251 |
| 0.786220396 | -0.732970377 | 0.463576497 | 0.875213251 |
| 2.608662157 | -0.732950241 | 0.463588779 | 0.875213251 |
| 0.33708067 | -0.732858795 | 0.463644557 | 0.875277913 |
| 1.556077474 | 0.73269725 | 0.463743101 | 0.875423299 |
| 1.54857853 | -0.732649343 | 0.463772328 | 0.875437824 |
| 0.451983412 | 0.732531597 | 0.463844164 | 0.875450806 |
| 0.265979141 | -0.732507435 | 0.463858906 | 0.875450806 |
| 0.193748187 | -0.732502162 | 0.463862123 | 0.875450806 |
| 0.576197206 | 0.732496902 | 0.463865333 | 0.875450806 |
| 0.68011762 | 0.732457973 | 0.463889086 | 0.875454996 |
| 0.746626388 | 0.73213102 | 0.464088602 | 0.875707693 |
| 3.240230752 | -0.732127109 | 0.464090989 | 0.875707693 |
| 1.229931405 | 0.732102713 | 0.464105878 | 0.875707693 |
| 0.5527953 | 0.73209737 | 0.464109139 | 0.875707693 |
| 3.232969589 | 0.732029958 | 0.464150283 | 0.875744011 |
| 1.075680883 | 0.731995253 | 0.464171465 | 0.875744011 |
| 3.235098743 | -0.731892569 | 0.464234142 | 0.875821621 |
| 0.279582916 | 0.731756594 | 0.464317147 | 0.875937572 |
| 3.235739921 | -0.731652599 | 0.464380635 | 0.876016697 |

| | | | |
| --- | --- | --- | --- |
| 0.312065155 | -0.731547916 | 0.464444548 | 0.876034017 |
| 2.014698865 | 0.731519388 | 0.464461967 | 0.876034017 |
| 0.807693693 | -0.731511143 | 0.464467001 | 0.876034017 |
| 0.416460261 | -0.731452184 | 0.464503001 | 0.876034017 |
| 0.635208252 | 0.731362533 | 0.464557744 | 0.876034017 |
| 0.608574017 | 0.73128772 | 0.46460343 | 0.876034017 |
| 0.637061265 | -0.731286207 | 0.464604353 | 0.876034017 |
| 1.937550005 | -0.731283738 | 0.464605861 | 0.876034017 |
| 0.360254956 | -0.731266805 | 0.464616202 | 0.876034017 |
| 0.190960794 | 0.731244899 | 0.46462958 | 0.876034017 |
| 0.345316923 | -0.731228099 | 0.464639839 | 0.876034017 |
| 3.227786122 | 0.731214125 | 0.464648374 | 0.876034017 |
| 0.658413391 | 0.731057664 | 0.464743932 | 0.876084556 |
| 3.24460775 | 0.73104377 | 0.464752418 | 0.876084556 |
| 0.158632187 | -0.731042384 | 0.464753265 | 0.876084556 |
| 0.178713653 | 0.731029114 | 0.46476137 | 0.876084556 |
| 2.584050095 | -0.730833966 | 0.464880574 | 0.876228008 |
| 2.584050095 | -0.730833966 | 0.464880574 | 0.876228008 |
| 1.524373554 | -0.730713574 | 0.464954122 | 0.876228968 |
| 0.216219361 | -0.730685312 | 0.464971389 | 0.876228968 |
| 2.064120537 | -0.730679899 | 0.464974696 | 0.876228968 |
| 1.541187646 | -0.73067667 | 0.464976669 | 0.876228968 |
| 0.128524483 | 0.73055604 | 0.465050371 | 0.876228968 |
| 2.041743549 | -0.730524924 | 0.465069384 | 0.876228968 |
| 1.159597283 | 0.73050397 | 0.465082187 | 0.876228968 |
| 3.246686337 | 0.730503827 | 0.465082275 | 0.876228968 |
| 0.120144873 | -0.730481058 | 0.465096187 | 0.876228968 |
| 0.266338922 | -0.730480391 | 0.465096595 | 0.876228968 |
| 0.187488435 | -0.730402998 | 0.465143886 | 0.8762744 |
| 0.255680518 | 0.730328042 | 0.465189691 | 0.8762744 |
| 3.230446974 | -0.730282649 | 0.465217432 | 0.8762744 |
| 0.200362455 | 0.73020125 | 0.465267179 | 0.8762744 |
| 2.644715313 | -0.73016023 | 0.465292249 | 0.8762744 |
| 0.471662748 | 0.730143414 | 0.465302527 | 0.8762744 |
| 2.604703915 | -0.730128007 | 0.465311944 | 0.8762744 |
| 1.538984382 | 0.730118129 | 0.465317981 | 0.8762744 |
| 0.145542589 | -0.730089281 | 0.465335613 | 0.8762744 |
| 1.130287788 | -0.730088266 | 0.465336233 | 0.8762744 |
| 3.235654314 | 0.729918947 | 0.46543973 | 0.876428702 |
| 1.22633128 | -0.729758764 | 0.465537654 | 0.876528055 |
| 0.692157948 | -0.729738439 | 0.465550081 | 0.876528055 |
| 0.503421922 | 0.729726845 | 0.465557169 | 0.876528055 |
| 1.506038828 | 0.729613468 | 0.465626488 | 0.876604368 |
| 0.990261259 | 0.729590024 | 0.465640822 | 0.876604368 |
| 0.308414984 | -0.729490172 | 0.465701877 | 0.876678717 |

| | | | |
|---|---|---|---|
| 0.715153821 | 0.729367524 | 0.465776878 | 0.876779309 |
| 3.233749882 | 0.72931914 | 0.465806467 | 0.876794413 |
| 2.009238883 | 0.729188885 | 0.465886129 | 0.876894266 |
| 1.551820612 | 0.729093992 | 0.46594417 | 0.876894266 |
| 0.146811757 | 0.729034531 | 0.46598054 | 0.876894266 |
| 0.142790509 | 0.729029511 | 0.465983611 | 0.876894266 |
| 0.329626721 | 0.728949265 | 0.466032698 | 0.876894266 |
| 0.585078043 | -0.728902085 | 0.466061559 | 0.876894266 |
| 0.731286618 | 0.728884163 | 0.466072523 | 0.876894266 |
| 0.597434565 | -0.728829972 | 0.466105675 | 0.876894266 |
| 0.209856803 | -0.728756533 | 0.466150605 | 0.876894266 |
| 2.024562117 | -0.728755119 | 0.46615147 | 0.876894266 |
| 3.231957118 | 0.728736517 | 0.466162851 | 0.876894266 |
| 3.24142681 | 0.728709503 | 0.466179379 | 0.876894266 |
| 0.270800046 | -0.728643811 | 0.466219572 | 0.876894266 |
| 0.143059801 | 0.728623897 | 0.466231756 | 0.876894266 |
| 0.116829404 | -0.728592717 | 0.466250835 | 0.876894266 |
| 0.2229675 | 0.728541014 | 0.466282472 | 0.876894266 |
| 0.224492686 | 0.728537341 | 0.466284719 | 0.876894266 |
| 0.103274918 | 0.728518069 | 0.466296512 | 0.876894266 |
| 0.252712999 | -0.728510372 | 0.466301222 | 0.876894266 |
| 0.148828658 | -0.728499881 | 0.466307641 | 0.876894266 |
| 0.683812152 | -0.72849205 | 0.466312434 | 0.876894266 |
| 0.432291969 | 0.728295472 | 0.466432733 | 0.877060614 |
| 0.484227147 | 0.728183921 | 0.466501007 | 0.877060614 |
| 0.295264875 | -0.728137262 | 0.466529566 | 0.877060614 |
| 0.421015486 | -0.728108591 | 0.466547115 | 0.877060614 |
| 0.232773321 | 0.728107758 | 0.466547625 | 0.877060614 |
| 0.123316288 | -0.728084828 | 0.466561661 | 0.877060614 |
| 0.913803155 | 0.728079638 | 0.466564837 | 0.877060614 |
| 0.300564981 | -0.728038332 | 0.466590122 | 0.877060614 |
| 1.190533134 | -0.7280303 | 0.466595039 | 0.877060614 |
| 0.710725144 | 0.727987348 | 0.466621331 | 0.877069488 |
| 0.101455952 | -0.727749868 | 0.466766718 | 0.877262205 |
| 0.643944508 | -0.727749383 | 0.466767015 | 0.877262205 |
| 0.343171843 | -0.727523344 | 0.46690542 | 0.877347287 |
| 0.577771043 | -0.727466368 | 0.466940311 | 0.877347287 |
| 0.577771043 | -0.727466368 | 0.466940311 | 0.877347287 |
| 0.577771043 | -0.727466368 | 0.466940311 | 0.877347287 |
| 0.577771043 | -0.727466368 | 0.466940311 | 0.877347287 |
| 0.158595701 | -0.727464007 | 0.466941757 | 0.877347287 |
| 0.195772751 | 0.727272119 | 0.467059274 | 0.877455177 |
| 0.417782434 | -0.727264976 | 0.467063649 | 0.877455177 |
| 0.39512985 | -0.727264531 | 0.467063922 | 0.877455177 |
| 0.361123797 | 0.727182946 | 0.467113892 | 0.877508507 |

| | | | |
|---|---|---|---|
| 0.57958901 | 0.727114405 | 0.467155875 | 0.877546829 |
| 0.247607181 | -0.727078768 | 0.467177704 | 0.87754729 |
| 0.205138515 | -0.726815137 | 0.467339209 | 0.877749057 |
| 0.518466794 | 0.726763158 | 0.467371056 | 0.877749057 |
| 0.657162055 | 0.72670487 | 0.467406769 | 0.877749057 |
| 0.330725677 | 0.726689757 | 0.467416029 | 0.877749057 |
| 0.3930673 | -0.726659732 | 0.467434427 | 0.877749057 |
| 0.579672889 | 0.726658776 | 0.467435013 | 0.877749057 |
| 3.236878044 | 0.726656776 | 0.467436238 | 0.877749057 |
| 0.386760091 | 0.72652762 | 0.467515382 | 0.877814985 |
| 0.340934776 | -0.726496613 | 0.467534383 | 0.877814985 |
| 2.627885122 | -0.726493781 | 0.467536118 | 0.877814985 |
| 0.217169453 | -0.726415429 | 0.467584136 | 0.8778646 |
| 1.026311452 | -0.726325659 | 0.467639153 | 0.877876185 |
| 0.15653824 | -0.726278743 | 0.467667908 | 0.877876185 |
| 0.69616163 | -0.726227899 | 0.467699072 | 0.877876185 |
| 1.092188268 | -0.726216682 | 0.467705947 | 0.877876185 |
| 1.996800463 | 0.726198502 | 0.46771709 | 0.877876185 |
| 0.673476349 | -0.726171936 | 0.467733374 | 0.877876185 |
| 2.635751301 | 0.726151439 | 0.467745938 | 0.877876185 |
| 0.62761372 | 0.726057379 | 0.467803596 | 0.877876185 |
| 0.446701864 | 0.725966303 | 0.467859429 | 0.877876185 |
| 0.111486687 | 0.725965955 | 0.467859641 | 0.877876185 |
| 2.615231024 | 0.72594972 | 0.467869595 | 0.877876185 |
| 0.462596487 | -0.725939526 | 0.467875844 | 0.877876185 |
| 1.687728672 | 0.725923795 | 0.467885489 | 0.877876185 |
| 1.082105129 | -0.725904273 | 0.467897457 | 0.877876185 |
| 0.760781965 | -0.725876993 | 0.467914182 | 0.877876185 |
| 0.18216801 | -0.725810873 | 0.46795472 | 0.877906218 |
| 0.250067089 | 0.725780449 | 0.467973374 | 0.877906218 |
| 1.043867631 | -0.72571125 | 0.468015804 | 0.877945306 |
| 0.077075658 | 0.725669705 | 0.468041278 | 0.877952585 |
| 0.812337266 | -0.725346625 | 0.468239409 | 0.878221541 |
| 0.265254534 | 0.725342384 | 0.46824201 | 0.878221541 |
| 0.937987957 | 0.725262282 | 0.46829114 | 0.878221541 |
| 0.262287383 | -0.725255145 | 0.468295518 | 0.878221541 |
| 1.595803745 | -0.725242739 | 0.468303128 | 0.878221541 |
| 1.912378768 | -0.725218814 | 0.468317802 | 0.878221541 |
| 0.269848748 | 0.725189373 | 0.468335862 | 0.878221541 |
| 0.529691169 | -0.725098715 | 0.468391473 | 0.878285315 |
| 0.429383901 | -0.725007482 | 0.468447441 | 0.878327788 |
| 0.405017632 | 0.724991363 | 0.468457329 | 0.878327788 |
| 0.281807262 | -0.724901322 | 0.46851257 | 0.878390854 |
| 1.082830289 | -0.724805146 | 0.468571578 | 0.878431481 |
| 0.36971397 | -0.724756718 | 0.468601293 | 0.878431481 |

| | | | |
|---|---|---|---|
| 0.088509679 | -0.724733132 | 0.468615765 | 0.878431481 |
| 0.26079672 | -0.724725154 | 0.468620661 | 0.878431481 |
| 1.98820297 | 0.724667086 | 0.468656292 | 0.878441018 |
| 1.101322069 | -0.724590916 | 0.468703034 | 0.878441018 |
| 0.165135608 | 0.724577957 | 0.468710986 | 0.878441018 |
| 1.643935303 | 0.724540549 | 0.468733943 | 0.878441018 |
| 3.231627437 | -0.724509151 | 0.468753211 | 0.878441018 |
| 0.195757708 | 0.724456007 | 0.468785826 | 0.878441018 |
| 0.195632646 | 0.724394475 | 0.468823591 | 0.878441018 |
| 0.346444728 | 0.724386727 | 0.468828346 | 0.878441018 |
| 0.127814491 | 0.724304755 | 0.468878658 | 0.878441018 |
| 0.180438217 | -0.724279002 | 0.468894466 | 0.878441018 |
| 0.367912206 | 0.724188418 | 0.468950068 | 0.878441018 |
| 1.180398736 | -0.724059554 | 0.469029174 | 0.878441018 |
| 0.409439168 | -0.724023388 | 0.469051377 | 0.878441018 |
| 1.616162358 | -0.724020765 | 0.469052987 | 0.878441018 |
| 0.195368618 | 0.723984848 | 0.469075038 | 0.878441018 |
| 0.289271994 | 0.723934296 | 0.469106073 | 0.878441018 |
| 0.445767254 | -0.723884565 | 0.469136607 | 0.878441018 |
| 2.034606863 | 0.723872611 | 0.469143946 | 0.878441018 |
| 2.000466132 | -0.72386044 | 0.469151419 | 0.878441018 |
| 0.270647536 | -0.723856188 | 0.469154029 | 0.878441018 |
| 1.997465664 | 0.723770114 | 0.46920688 | 0.878441018 |
| 0.411581076 | -0.723735499 | 0.469228135 | 0.878441018 |
| 0.908529837 | -0.723675879 | 0.469264745 | 0.878441018 |
| 0.765520533 | -0.723658632 | 0.469275336 | 0.878441018 |
| 0.261868237 | -0.723633746 | 0.469290618 | 0.878441018 |
| 1.261256842 | -0.723604913 | 0.469308325 | 0.878441018 |
| 0.119122996 | 0.723583861 | 0.469321252 | 0.878441018 |
| 2.091872619 | -0.72358226 | 0.469322235 | 0.878441018 |
| 1.058251127 | 0.723575236 | 0.469326549 | 0.878441018 |
| 0.1532734 | -0.723434979 | 0.469412688 | 0.878441018 |
| 0.576337718 | -0.723329412 | 0.469477527 | 0.878441018 |
| 0.106699483 | 0.723323257 | 0.469481308 | 0.878441018 |
| 0.188251523 | 0.723284357 | 0.469505201 | 0.878441018 |
| 0.302870173 | 0.723263222 | 0.469518184 | 0.878441018 |
| 0.240956175 | 0.723225875 | 0.469541125 | 0.878441018 |
| 3.228847811 | 0.723222618 | 0.469543125 | 0.878441018 |
| 0.551246337 | -0.723205457 | 0.469553667 | 0.878441018 |
| 0.158869425 | -0.723152234 | 0.469586361 | 0.878441018 |
| 2.095693679 | 0.723116487 | 0.469608321 | 0.878441018 |
| 3.238104775 | 0.72308472 | 0.469627836 | 0.878441018 |
| 0.165151944 | -0.72308352 | 0.469628574 | 0.878441018 |
| 0.340435032 | -0.72304599 | 0.46965163 | 0.878441018 |
| 0.454762108 | -0.722969541 | 0.469698597 | 0.878441018 |

| | | | |
|---|---|---|---|
| 1.558287666 | 0.72288534 | 0.469750331 | 0.878441018 |
| 2.758573848 | 0.722849807 | 0.469772163 | 0.878441018 |
| 2.758573848 | 0.722849807 | 0.469772163 | 0.878441018 |
| 2.758573848 | 0.722849807 | 0.469772163 | 0.878441018 |
| 2.758573848 | 0.722849807 | 0.469772163 | 0.878441018 |
| 0.280663641 | 0.722795069 | 0.469805797 | 0.878441018 |
| 2.044999119 | -0.722769953 | 0.46982123 | 0.878441018 |
| 0.25610756 | 0.722761499 | 0.469826425 | 0.878441018 |
| 3.231959938 | -0.722722453 | 0.469850418 | 0.878441018 |
| 2.113035107 | -0.722701283 | 0.469863427 | 0.878441018 |
| 0.421191549 | 0.722696456 | 0.469866394 | 0.878441018 |
| 3.228652143 | 0.722609784 | 0.469919655 | 0.878441018 |
| 0.302565809 | -0.722609281 | 0.469919964 | 0.878441018 |
| 0.376431308 | 0.722453281 | 0.470015839 | 0.878441018 |
| 0.378633377 | -0.722424496 | 0.470033531 | 0.878441018 |
| 1.602728675 | -0.722403255 | 0.470046586 | 0.878441018 |
| 0.340336387 | 0.722328806 | 0.470092346 | 0.878441018 |
| 0.428350898 | 0.722295495 | 0.470112822 | 0.878441018 |
| 1.982038205 | -0.722291665 | 0.470115176 | 0.878441018 |
| 3.231516008 | 0.722289433 | 0.470116548 | 0.878441018 |
| 0.228304869 | -0.722282807 | 0.470120621 | 0.878441018 |
| 2.055632189 | -0.722276942 | 0.470124227 | 0.878441018 |
| 0.487000005 | -0.722272576 | 0.47012691 | 0.878441018 |
| 1.559509602 | 0.72223067 | 0.47015267 | 0.878441018 |
| 0.100899771 | -0.722190871 | 0.470177135 | 0.878441018 |
| 0.671794836 | -0.722164561 | 0.470193309 | 0.878441018 |
| 0.596336893 | -0.722100067 | 0.470232957 | 0.878441018 |
| 0.592421124 | -0.722082925 | 0.470243496 | 0.878441018 |
| 0.437395715 | 0.72205699 | 0.47025944 | 0.878441018 |
| 2.133265696 | -0.721984381 | 0.47030408 | 0.878441018 |
| 2.059527755 | 0.721939487 | 0.470331683 | 0.878441018 |
| 0.080214946 | -0.721926912 | 0.470339414 | 0.878441018 |
| 0.756153966 | 0.721910368 | 0.470349586 | 0.878441018 |
| 1.200210817 | 0.721908464 | 0.470350757 | 0.878441018 |
| 0.353000195 | -0.721904412 | 0.470353249 | 0.878441018 |
| 1.012337116 | -0.721844104 | 0.47039033 | 0.878441018 |
| 0.158710424 | 0.72183733 | 0.470394495 | 0.878441018 |
| 1.091215684 | 0.721833618 | 0.470396778 | 0.878441018 |
| 0.432668172 | -0.721832592 | 0.470397409 | 0.878441018 |
| 0.098133209 | 0.721732692 | 0.470458839 | 0.878503344 |
| 0.190487998 | -0.721688865 | 0.47048579 | 0.878503344 |
| 0.362057634 | 0.721672904 | 0.470495605 | 0.878503344 |
| 3.236236351 | 0.72162414 | 0.470525593 | 0.878518992 |
| 0.182188704 | 0.721483296 | 0.470612214 | 0.878640373 |
| 0.83554891 | 0.72130509 | 0.470721826 | 0.878765058 |

| | | | |
|---|---|---|---|
| 0.786064286 | 0.72128855 | 0.470732 | 0.878765058 |
| 0.331752054 | 0.721269306 | 0.470743838 | 0.878765058 |
| 0.236532163 | 0.721208576 | 0.470781196 | 0.87879273 |
| 1.685852621 | -0.721174937 | 0.47080189 | 0.87879273 |
| 0.376003988 | -0.721133352 | 0.470827473 | 0.878800137 |
| 0.781021756 | 0.721029239 | 0.470891525 | 0.878821187 |
| 0.211978049 | 0.721019257 | 0.470897667 | 0.878821187 |
| 0.166064852 | 0.720977074 | 0.47092362 | 0.878821187 |
| 3.240668274 | -0.72097449 | 0.47092521 | 0.878821187 |
| 0.517405301 | 0.720910594 | 0.470964524 | 0.878841427 |
| 2.696238934 | 0.720812482 | 0.471024895 | 0.878841427 |
| 0.205808995 | 0.720769947 | 0.471051069 | 0.878841427 |
| 0.591042978 | 0.720719592 | 0.471082056 | 0.878841427 |
| 3.240184437 | 0.720699141 | 0.471094641 | 0.878841427 |
| 0.850483433 | -0.720687759 | 0.471101646 | 0.878841427 |
| 0.189726067 | -0.720625601 | 0.471139898 | 0.878841427 |
| 0.118188006 | 0.720601985 | 0.471154432 | 0.878841427 |
| 0.492033345 | -0.720562162 | 0.471178941 | 0.878841427 |
| 0.215320156 | -0.720550627 | 0.47118604 | 0.878841427 |
| 2.503090855 | 0.720543711 | 0.471190297 | 0.878841427 |
| 2.607707067 | 0.720488725 | 0.47122414 | 0.878841427 |
| 0.170966447 | -0.720452752 | 0.471246281 | 0.878841427 |
| 0.068797607 | 0.720444476 | 0.471251374 | 0.878841427 |
| 0.56280439 | -0.72036531 | 0.471300103 | 0.878841427 |
| 1.343695637 | 0.720350166 | 0.471309425 | 0.878841427 |
| 2.057605156 | 0.720349371 | 0.471309914 | 0.878841427 |
| 0.382250973 | -0.720320142 | 0.471327906 | 0.878841427 |
| 0.380870631 | 0.720252046 | 0.471369824 | 0.878841427 |
| 0.790318681 | -0.72024799 | 0.471372321 | 0.878841427 |
| 0.134939559 | -0.720184726 | 0.471411267 | 0.878841427 |
| 1.014580684 | 0.720184191 | 0.471411596 | 0.878841427 |
| 0.697605257 | -0.720132762 | 0.471443258 | 0.878860154 |
| 0.156813445 | 0.720054859 | 0.471491219 | 0.878899148 |
| 0.593627464 | -0.719968047 | 0.471544669 | 0.878899148 |
| 1.068827395 | 0.71995799 | 0.471550862 | 0.878899148 |
| 0.522372354 | 0.719914591 | 0.471577584 | 0.878899148 |
| 0.60019115 | -0.719880003 | 0.471598881 | 0.878899148 |
| 0.444268472 | 0.719876044 | 0.471601319 | 0.878899148 |
| 1.148937427 | 0.719820487 | 0.47163553 | 0.878899148 |
| 0.412990112 | 0.719816774 | 0.471637816 | 0.878899148 |
| 1.181590653 | 0.719782816 | 0.471658727 | 0.878899148 |
| 0.221061634 | -0.719699252 | 0.471710187 | 0.878954756 |
| 0.330598633 | 0.719536106 | 0.471810664 | 0.87910169 |
| 2.048378935 | -0.71942999 | 0.471876024 | 0.879164974 |
| 0.564586478 | -0.71941075 | 0.471887875 | 0.879164974 |

| | | | |
|---|---|---|---|
| 0.155785545 | 0.719313138 | 0.471948003 | 0.879233738 |
| 2.079165169 | 0.719280621 | 0.471968034 | 0.879233738 |
| 0.319728032 | 0.719193687 | 0.472021589 | 0.879283058 |
| 1.583329738 | -0.719146557 | 0.472050624 | 0.879283058 |
| 3.228476312 | -0.719107071 | 0.472074951 | 0.879283058 |
| 0.772778345 | 0.719097229 | 0.472081014 | 0.879283058 |
| 3.232328981 | -0.718994908 | 0.472144057 | 0.879324798 |
| 2.028279344 | -0.718990653 | 0.472146679 | 0.879324798 |
| 0.469285643 | -0.718921125 | 0.472189519 | 0.879364304 |
| 1.552155075 | 0.718870162 | 0.472220923 | 0.879382507 |
| 0.641172973 | 0.718774516 | 0.472279862 | 0.879451984 |
| 0.148712176 | -0.718728104 | 0.472308464 | 0.879464965 |
| 0.108890329 | -0.718612146 | 0.472379928 | 0.879557753 |
| 0.257754974 | -0.718503456 | 0.472446917 | 0.879642202 |
| 3.233256929 | 0.718460941 | 0.472473123 | 0.879650711 |
| 1.568892509 | 0.718363202 | 0.47253337 | 0.879722595 |
| 0.227798879 | -0.718289572 | 0.472578758 | 0.879743566 |
| 0.356710398 | 0.718274441 | 0.472588087 | 0.879743566 |
| 0.141200735 | 0.718233461 | 0.47261335 | 0.879743566 |
| 1.58282771 | -0.718204531 | 0.472631185 | 0.879743566 |
| 0.690724805 | 0.718146296 | 0.472667087 | 0.879770117 |
| 1.169186544 | -0.718093757 | 0.472699479 | 0.879779639 |
| 0.415792556 | -0.718067805 | 0.47271548 | 0.879779639 |
| 0.45580043 | -0.717916692 | 0.472808655 | 0.879893624 |
| 0.224965118 | -0.717854004 | 0.472847311 | 0.879893624 |
| 0.721995286 | 0.717838677 | 0.472856763 | 0.879893624 |
| 0.27285556 | 0.71782809 | 0.472863291 | 0.879893624 |
| 0.293042463 | 0.717712562 | 0.472934536 | 0.879923016 |
| 1.285666409 | 0.717687356 | 0.472950081 | 0.879923016 |
| 0.6585562 | -0.717664486 | 0.472964186 | 0.879923016 |
| 1.2380129 | 0.717662104 | 0.472965655 | 0.879923016 |
| 0.528529116 | 0.717471732 | 0.473083073 | 0.879932814 |
| 0.491923767 | 0.717459072 | 0.473090882 | 0.879932814 |
| 2.010986621 | -0.717429703 | 0.473108997 | 0.879932814 |
| 2.098281275 | 0.717407758 | 0.473122534 | 0.879932814 |
| 0.678896726 | 0.717382418 | 0.473138165 | 0.879932814 |
| 0.322798108 | 0.717381725 | 0.473138593 | 0.879932814 |
| 1.580356453 | -0.717302696 | 0.473187344 | 0.879932814 |
| 1.580356453 | -0.717302696 | 0.473187344 | 0.879932814 |
| 1.580356453 | -0.717302696 | 0.473187344 | 0.879932814 |
| 1.580356453 | -0.717302696 | 0.473187344 | 0.879932814 |
| 0.626279138 | -0.717195936 | 0.473253206 | 0.87998344 |
| 0.256507429 | 0.7171884 | 0.473257856 | 0.87998344 |
| 0.126634189 | 0.717126934 | 0.473295778 | 0.879990376 |
| 0.20765835 | -0.717112192 | 0.473304874 | 0.879990376 |

| | | | |
|---|---|---|---|
| 2.575832977 | -0.716996841 | 0.473376046 | 0.880074465 |
| 0.137075381 | 0.716968728 | 0.473393393 | 0.880074465 |
| 0.622324709 | -0.71686179 | 0.47345938 | 0.880156897 |
| 0.14840785 | 0.716774704 | 0.473513123 | 0.880187209 |
| 1.084265772 | -0.716745747 | 0.473530993 | 0.880187209 |
| 0.150580468 | 0.716678718 | 0.473572361 | 0.880187209 |
| 0.37958448 | 0.71662401 | 0.473606125 | 0.880187209 |
| 0.349317695 | -0.716568181 | 0.473640583 | 0.880187209 |
| 0.333621062 | 0.71652668 | 0.4736662 | 0.880187209 |
| 1.15282957 | 0.716524722 | 0.473667408 | 0.880187209 |
| 2.664290525 | 0.716499671 | 0.47368287 | 0.880187209 |
| 0.327080798 | 0.716498943 | 0.47368332 | 0.880187209 |
| 1.08975549 | -0.716480241 | 0.473694864 | 0.880187209 |
| 1.203390414 | -0.716436318 | 0.473721976 | 0.880187209 |
| 0.438912183 | 0.71641446 | 0.473735469 | 0.880187209 |
| 1.098871515 | -0.716246551 | 0.473839124 | 0.880316738 |
| 2.617252296 | 0.716231383 | 0.473848488 | 0.880316738 |
| 0.35284082 | -0.716179719 | 0.473880385 | 0.880335771 |
| 1.227899495 | 0.71611283 | 0.473921682 | 0.880367376 |
| 0.088807542 | 0.716071593 | 0.473947143 | 0.880367376 |
| 0.158478424 | 0.716046954 | 0.473962357 | 0.880367376 |
| 0.145371048 | -0.715962387 | 0.474014574 | 0.880424146 |
| 0.939836677 | -0.715878841 | 0.474066165 | 0.880452169 |
| 0.507862567 | 0.715839494 | 0.474090463 | 0.880452169 |
| 0.313293565 | -0.715812038 | 0.474107418 | 0.880452169 |
| 1.083676756 | -0.715797686 | 0.474116282 | 0.880452169 |
| 2.606765162 | 0.715677261 | 0.474190655 | 0.880512626 |
| 0.114098191 | 0.715654329 | 0.474204818 | 0.880512626 |
| 1.603544109 | -0.715617592 | 0.474227508 | 0.880512626 |
| 0.707801691 | 0.715602852 | 0.474236612 | 0.880512626 |
| 0.207468754 | -0.715569648 | 0.474257121 | 0.880512626 |
| 0.370003298 | 0.715443465 | 0.474335063 | 0.880617123 |
| 2.027468264 | 0.715304123 | 0.474421141 | 0.880736714 |
| 0.417642215 | 0.71518268 | 0.47449617 | 0.880835781 |
| 0.168811489 | 0.715033157 | 0.474588555 | 0.880878684 |
| 0.186429137 | -0.715000643 | 0.474608646 | 0.880878684 |
| 0.126442543 | 0.714968406 | 0.474628566 | 0.880878684 |
| 3.245826726 | -0.714934569 | 0.474649475 | 0.880878684 |
| 0.315365961 | 0.714914588 | 0.474661823 | 0.880878684 |
| 0.706698595 | -0.714902282 | 0.474669427 | 0.880878684 |
| 0.284387202 | -0.714893497 | 0.474674856 | 0.880878684 |
| 0.114283479 | 0.714864773 | 0.474692606 | 0.880878684 |
| 1.214873838 | 0.714801018 | 0.474732006 | 0.880907659 |
| 0.097047561 | 0.71474935 | 0.474763938 | 0.880907659 |
| 0.133111511 | 0.714727526 | 0.474777425 | 0.880907659 |

| | | | |
|---|---|---|---|
| 0.995371629 | -0.714699276 | 0.474794885 | 0.880907659 |
| 3.246917053 | 0.714587329 | 0.474864077 | 0.880920859 |
| 1.510709865 | -0.714547986 | 0.474888395 | 0.880920859 |
| 1.020804565 | -0.714541529 | 0.474892386 | 0.880920859 |
| 1.056069861 | 0.714503222 | 0.474916065 | 0.880920859 |
| 0.217253961 | -0.714391288 | 0.474985258 | 0.880920859 |
| 0.452657336 | -0.71437192 | 0.474997231 | 0.880920859 |
| 0.229858236 | 0.714353282 | 0.475008753 | 0.880920859 |
| 0.30496078 | 0.714349588 | 0.475011037 | 0.880920859 |
| 1.627899409 | 0.714342632 | 0.475015336 | 0.880920859 |
| 0.32447511 | 0.714337246 | 0.475018666 | 0.880920859 |
| 0.788623602 | -0.71429219 | 0.475046521 | 0.880923888 |
| 0.180365647 | -0.71426176 | 0.475065333 | 0.880923888 |
| 2.638916179 | -0.714229466 | 0.475085299 | 0.880923888 |
| 0.449432399 | -0.714113994 | 0.475156693 | 0.881009618 |
| 0.279991441 | -0.714060599 | 0.475189709 | 0.881009618 |
| 0.090369421 | -0.714049551 | 0.47519654 | 0.881009618 |
| 0.250715212 | 0.71400579 | 0.475223599 | 0.881014239 |
| 0.14902057 | -0.713975434 | 0.47524237 | 0.881014239 |
| 0.564481069 | 0.713884145 | 0.475298822 | 0.881040192 |
| 0.204944366 | -0.713829187 | 0.47533281 | 0.881040192 |
| 2.119759456 | -0.713805152 | 0.475347673 | 0.881040192 |
| 1.862921447 | -0.713785396 | 0.475359891 | 0.881040192 |
| 1.624593496 | -0.713752711 | 0.475380106 | 0.881040192 |
| 0.761611884 | -0.713699273 | 0.475413156 | 0.881040192 |
| 0.274452447 | -0.713687477 | 0.475420452 | 0.881040192 |
| 1.52919434 | 0.713623255 | 0.475460174 | 0.881040192 |
| 0.333927974 | 0.713603975 | 0.475472099 | 0.881040192 |
| 0.500336375 | -0.713602412 | 0.475473066 | 0.881040192 |
| 0.346134568 | -0.713473738 | 0.475552658 | 0.881133714 |
| 0.419652853 | -0.713450747 | 0.47556688 | 0.881133714 |
| 0.569936368 | -0.713362141 | 0.475621694 | 0.881185 |
| 0.226880439 | 0.713335934 | 0.475637907 | 0.881185 |
| 0.617992935 | 0.713261526 | 0.47568394 | 0.881226454 |
| 0.528853163 | -0.7132297 | 0.475703631 | 0.881226454 |
| 1.168612525 | -0.713185409 | 0.475731034 | 0.881233845 |
| 0.091763914 | 0.713141734 | 0.475758057 | 0.881233845 |
| 1.570208521 | -0.713051347 | 0.475813984 | 0.881233845 |
| 0.20007242 | 0.713044505 | 0.475818218 | 0.881233845 |
| 0.697572195 | 0.713021138 | 0.475832677 | 0.881233845 |
| 0.93375255 | -0.713013076 | 0.475837666 | 0.881233845 |
| 1.55240807 | 0.712833386 | 0.475948863 | 0.881271743 |
| 0.135178699 | -0.712817381 | 0.475958769 | 0.881271743 |
| 0.106288163 | -0.712797965 | 0.475970785 | 0.881271743 |
| 0.260209458 | 0.712759729 | 0.475994449 | 0.881271743 |

| | | | |
|---|---|---|---|
| 0.335873422 | -0.712709733 | 0.476025392 | 0.881271743 |
| 2.676051482 | -0.71270841 | 0.476026211 | 0.881271743 |
| 0.556564838 | -0.712699484 | 0.476031736 | 0.881271743 |
| 0.325972894 | -0.712659095 | 0.476056734 | 0.881271743 |
| 0.161962089 | 0.712653686 | 0.476060082 | 0.881271743 |
| 0.288377013 | 0.712600706 | 0.476092875 | 0.881271743 |
| 0.394718503 | -0.712594757 | 0.476096557 | 0.881271743 |
| 0.459216907 | 0.71255221 | 0.476122893 | 0.881280369 |
| 1.166529471 | -0.712463023 | 0.476178101 | 0.881342433 |
| 0.35285573 | 0.712345552 | 0.476250823 | 0.881436906 |
| 2.621373738 | -0.712300024 | 0.476279009 | 0.881448949 |
| 1.493300239 | -0.712201561 | 0.47633997 | 0.881494343 |
| 1.624345537 | -0.712091935 | 0.476407848 | 0.881494343 |
| 0.216123745 | -0.712081388 | 0.476414379 | 0.881494343 |
| 2.051297061 | -0.712057598 | 0.47642911 | 0.881494343 |
| 0.331317488 | 0.71205235 | 0.476432359 | 0.881494343 |
| 0.232326102 | -0.712037241 | 0.476441715 | 0.881494343 |
| 1.689800112 | -0.712015299 | 0.476455302 | 0.881494343 |
| 0.517549553 | -0.711936493 | 0.476504103 | 0.881544516 |
| 0.276191406 | 0.7118963 | 0.476528994 | 0.881549007 |
| 0.163586319 | -0.71186255 | 0.476549895 | 0.881549007 |
| 3.245264185 | -0.711790425 | 0.476594563 | 0.881591526 |
| 0.120995235 | 0.711730416 | 0.476631729 | 0.88160125 |
| 0.212715957 | -0.711711917 | 0.476643187 | 0.88160125 |
| 0.528822005 | 0.711660222 | 0.476675205 | 0.881620365 |
| 0.366537001 | -0.711613705 | 0.476704018 | 0.88163355 |
| 0.39426202 | 0.711576017 | 0.476727362 | 0.881636621 |
| 0.565965051 | -0.711464107 | 0.476796686 | 0.881724718 |
| 0.784682491 | -0.711374102 | 0.476852443 | 0.881774201 |
| 1.509579907 | 0.711350897 | 0.476866819 | 0.881774201 |
| 0.247765036 | -0.711308184 | 0.476893281 | 0.88178303 |
| 0.336132922 | 0.711260207 | 0.476923006 | 0.881797889 |
| 0.524123414 | -0.711135372 | 0.477000352 | 0.881843592 |
| 0.469152647 | 0.711133783 | 0.477001337 | 0.881843592 |
| 3.237557769 | -0.711076451 | 0.477036862 | 0.881843592 |
| 3.236977078 | -0.711073996 | 0.477038383 | 0.881843592 |
| 0.660805631 | 0.71104529 | 0.477056171 | 0.881843592 |
| 0.144560585 | 0.710995255 | 0.477087176 | 0.881852169 |
| 0.14137777 | -0.710812153 | 0.477200649 | 0.881852169 |
| 1.998139236 | -0.710773763 | 0.477224441 | 0.881852169 |
| 0.211078805 | 0.710773401 | 0.477224666 | 0.881852169 |
| 0.274399817 | 0.710755196 | 0.477235949 | 0.881852169 |
| 2.598197752 | -0.710713048 | 0.477262072 | 0.881852169 |
| 2.590903316 | -0.710709648 | 0.47726418 | 0.881852169 |
| 2.590903316 | -0.710709648 | 0.47726418 | 0.881852169 |

| | | | |
|---|---|---|---|
| 2.590903316 | -0.710709648 | 0.47726418 | 0.881852169 |
| 2.033255417 | -0.710687824 | 0.477277706 | 0.881852169 |
| 2.630450442 | 0.710624326 | 0.477317064 | 0.881856896 |
| 3.241425795 | -0.710613712 | 0.477323644 | 0.881856896 |
| 0.179061223 | 0.710574268 | 0.477348094 | 0.881861995 |
| 1.210343736 | 0.710364632 | 0.47747805 | 0.881997673 |
| 2.626921872 | 0.710340764 | 0.477492847 | 0.881997673 |
| 0.277068139 | 0.710281183 | 0.477529786 | 0.881997673 |
| 0.117680449 | -0.710240824 | 0.477554809 | 0.881997673 |
| 0.563649247 | -0.710222099 | 0.477566419 | 0.881997673 |
| 0.14320565 | 0.710139876 | 0.4776174 | 0.881997673 |
| 0.150140947 | 0.710053134 | 0.477671188 | 0.881997673 |
| 0.231448248 | 0.710038502 | 0.477680261 | 0.881997673 |
| 0.512779838 | -0.710035439 | 0.47768216 | 0.881997673 |
| 0.505265602 | -0.71000162 | 0.477703132 | 0.881997673 |
| 0.281718903 | 0.709990224 | 0.477710198 | 0.881997673 |
| 0.327455704 | -0.709981256 | 0.47771576 | 0.881997673 |
| 0.314285517 | -0.709956289 | 0.477731243 | 0.881997673 |
| 0.473331206 | -0.709953627 | 0.477732894 | 0.881997673 |
| 0.216949455 | -0.70993099 | 0.477746932 | 0.881997673 |
| 0.684287864 | -0.709892808 | 0.477770611 | 0.882001339 |
| 0.449798597 | -0.709767634 | 0.477848243 | 0.882104603 |
| 0.319132882 | -0.70944879 | 0.47804602 | 0.882365369 |
| 0.865739215 | -0.709409267 | 0.478070539 | 0.882365369 |
| 0.105774882 | -0.709374124 | 0.478092341 | 0.882365369 |
| 2.02076584 | 0.709358993 | 0.478101729 | 0.882365369 |
| 2.079842934 | 0.709334743 | 0.478116773 | 0.882365369 |
| 0.535833976 | -0.709329999 | 0.478119717 | 0.882365369 |
| 1.08257771 | -0.709105763 | 0.478258847 | 0.882574385 |
| 0.212595 | -0.709077493 | 0.478276389 | 0.882574385 |
| 0.727111053 | -0.709014361 | 0.478315565 | 0.882583109 |
| 2.661900848 | -0.708999912 | 0.478324532 | 0.882583109 |
| 0.643238589 | -0.708920657 | 0.478373715 | 0.882633805 |
| 0.82125686 | 0.708712389 | 0.478502975 | 0.88279493 |
| 0.385678504 | -0.708677521 | 0.478524617 | 0.88279493 |
| 2.606230034 | 0.708675002 | 0.478526181 | 0.88279493 |
| 1.25670319 | 0.708609462 | 0.478566863 | 0.882829923 |
| 0.52160797 | 0.708484144 | 0.478644655 | 0.8829152 |
| 0.171218981 | 0.70846503 | 0.478656521 | 0.8829152 |
| 0.212839172 | 0.708340509 | 0.478733826 | 0.882985024 |
| 3.234252303 | 0.708334093 | 0.47873781 | 0.882985024 |
| 0.245789198 | -0.708238671 | 0.478797055 | 0.882987775 |
| 0.149778575 | 0.708235023 | 0.47879932 | 0.882987775 |
| 0.073177045 | 0.708092354 | 0.478887908 | 0.882987775 |
| 0.189358758 | -0.708066873 | 0.47890373 | 0.882987775 |

| | | | |
|---|---|---|---|
| 0.601365085 | -0.708037967 | 0.478921681 | 0.882987775 |
| 0.414550446 | -0.708021737 | 0.478931759 | 0.882987775 |
| 0.318240317 | -0.707987901 | 0.478952771 | 0.882987775 |
| 2.048924419 | 0.70798082 | 0.478957168 | 0.882987775 |
| 1.03848077 | -0.70793185 | 0.47898758 | 0.882987775 |
| 1.201988652 | 0.707882244 | 0.479018387 | 0.882987775 |
| 0.568997305 | -0.70788085 | 0.479019253 | 0.882987775 |
| 0.312240745 | -0.707808361 | 0.479064274 | 0.882987775 |
| 3.237232158 | 0.707769505 | 0.479088407 | 0.882987775 |
| 0.18481181 | 0.707767885 | 0.479089413 | 0.882987775 |
| 0.641048662 | 0.707755289 | 0.479097236 | 0.882987775 |
| 0.308681916 | -0.707727041 | 0.479114782 | 0.882987775 |
| 0.069264379 | -0.70767201 | 0.479148963 | 0.882987775 |
| 0.381879832 | 0.70761899 | 0.479181897 | 0.882987775 |
| 0.292802794 | 0.707615621 | 0.479183989 | 0.882987775 |
| 0.762912431 | -0.707585063 | 0.479202971 | 0.882987775 |
| 1.214501446 | 0.707551303 | 0.479223943 | 0.882987775 |
| 2.038980825 | -0.707541879 | 0.479229797 | 0.882987775 |
| 0.422589207 | 0.707419215 | 0.479305999 | 0.882987775 |
| 2.575148736 | 0.70740655 | 0.479313868 | 0.882987775 |
| 2.624738513 | -0.707404066 | 0.479315411 | 0.882987775 |
| 0.357203693 | 0.707399795 | 0.479318064 | 0.882987775 |
| 0.572042305 | 0.707387549 | 0.479325672 | 0.882987775 |
| 0.172363361 | -0.70728028 | 0.479392318 | 0.883022468 |
| 1.637685751 | 0.70725066 | 0.479410722 | 0.883022468 |
| 0.632063507 | -0.707176802 | 0.479456613 | 0.883022468 |
| 0.975467296 | -0.707114257 | 0.479495477 | 0.883022468 |
| 0.188637606 | -0.707093942 | 0.479508101 | 0.883022468 |
| 2.03703177 | 0.707040937 | 0.479541038 | 0.883022468 |
| 2.031048272 | 0.706971954 | 0.479583907 | 0.883022468 |
| 0.299653332 | 0.706969002 | 0.479585741 | 0.883022468 |
| 0.249488003 | -0.706963469 | 0.47958918 | 0.883022468 |
| 0.110614355 | 0.706936118 | 0.479606177 | 0.883022468 |
| 0.689416564 | -0.706906692 | 0.479624465 | 0.883022468 |
| 0.09169595 | -0.706893792 | 0.479632482 | 0.883022468 |
| 0.128870937 | 0.706874079 | 0.479644734 | 0.883022468 |
| 0.178071311 | -0.70686177 | 0.479652384 | 0.883022468 |
| 0.326824424 | 0.706827217 | 0.479673859 | 0.883022468 |
| 0.627798505 | -0.706798032 | 0.479691998 | 0.883022468 |
| 1.590442931 | 0.706746791 | 0.479723846 | 0.883026483 |
| 0.203807283 | -0.706687935 | 0.479760429 | 0.883026483 |
| 3.239747844 | 0.706674391 | 0.479768847 | 0.883026483 |
| 0.734631004 | 0.706633876 | 0.479794031 | 0.883026483 |
| 1.510420484 | 0.706619816 | 0.479802771 | 0.883026483 |
| 0.503576372 | -0.706566115 | 0.479836152 | 0.883047947 |

| | | | |
|---|---|---|---|
| 0.265324275 | -0.70652897 | 0.479859243 | 0.883050472 |
| 3.232957274 | 0.706447434 | 0.479909932 | 0.883103779 |
| 0.134652358 | 0.706260918 | 0.480025893 | 0.883164464 |
| 0.110370132 | 0.706259918 | 0.480026515 | 0.883164464 |
| 0.330519671 | -0.706250536 | 0.480032348 | 0.883164464 |
| 0.335148105 | -0.706213553 | 0.480055343 | 0.883164464 |
| 0.641937659 | -0.706207864 | 0.480058881 | 0.883164464 |
| 1.992954903 | -0.706184769 | 0.480073241 | 0.883164464 |
| 0.081771578 | -0.706084711 | 0.480135459 | 0.88319108 |
| 0.610579664 | -0.706052445 | 0.480155523 | 0.88319108 |
| 0.363538004 | -0.706007024 | 0.480183769 | 0.88319108 |
| 0.110246182 | -0.705986546 | 0.480196504 | 0.88319108 |
| 2.032884389 | 0.705977079 | 0.480202391 | 0.88319108 |
| 0.278241966 | 0.705884847 | 0.480259752 | 0.88319108 |
| 0.562127254 | 0.705879322 | 0.480263188 | 0.88319108 |
| 0.562127254 | 0.705879322 | 0.480263188 | 0.88319108 |
| 0.383946387 | -0.70583967 | 0.480287849 | 0.88319108 |
| 0.716481745 | 0.705812201 | 0.480304933 | 0.88319108 |
| 0.463266612 | 0.705736079 | 0.48035228 | 0.883238196 |
| 0.29508116 | 0.705627862 | 0.480419593 | 0.883322019 |
| 0.183184683 | -0.705487542 | 0.480506882 | 0.883442562 |
| 0.849326464 | 0.705379073 | 0.480574364 | 0.883526678 |
| 0.487006668 | -0.705248993 | 0.480655297 | 0.883631339 |
| 2.641982178 | 0.705197497 | 0.480687339 | 0.883631339 |
| 3.233704613 | -0.705158044 | 0.480711888 | 0.883631339 |
| 1.219837249 | 0.70512392 | 0.480733122 | 0.883631339 |
| 0.26650344 | -0.705068957 | 0.480767324 | 0.883631339 |
| 0.151816322 | -0.705050921 | 0.480778548 | 0.883631339 |
| 2.066480601 | 0.704919975 | 0.480860039 | 0.883631339 |
| 0.302719031 | 0.704905542 | 0.480869021 | 0.883631339 |
| 0.298030763 | 0.70484152 | 0.480908867 | 0.883631339 |
| 2.062507846 | -0.704776304 | 0.480949457 | 0.883631339 |
| 2.07344205 | -0.704710157 | 0.480990629 | 0.883631339 |
| 0.707848589 | -0.704696365 | 0.480999214 | 0.883631339 |
| 0.18967208 | -0.704663473 | 0.481019688 | 0.883631339 |
| 0.237494185 | 0.70466 | 0.48102185 | 0.883631339 |
| 2.007899554 | 0.704548469 | 0.481091277 | 0.883631339 |
| 2.594511211 | 0.704547459 | 0.481091905 | 0.883631339 |
| 1.505978545 | 0.70448743 | 0.481129275 | 0.883631339 |
| 1.036409307 | -0.704461459 | 0.481145443 | 0.883631339 |
| 0.803029052 | -0.704458518 | 0.481147274 | 0.883631339 |
| 0.953633186 | 0.704442721 | 0.481157109 | 0.883631339 |
| 0.254154472 | 0.704388456 | 0.481190893 | 0.883631339 |
| 1.485852626 | -0.704297116 | 0.481247762 | 0.883631339 |
| 1.485852626 | -0.704297116 | 0.481247762 | 0.883631339 |

| | | | |
|---|---|---|---|
| 0.439582364 | 0.704296466 | 0.481248166 | 0.883631339 |
| 0.219875221 | -0.704278455 | 0.481259381 | 0.883631339 |
| 0.133629926 | 0.704266936 | 0.481266553 | 0.883631339 |
| 0.34907299 | 0.70426246 | 0.48126934 | 0.883631339 |
| 0.08987455 | -0.704240202 | 0.481283199 | 0.883631339 |
| 2.013067778 | 0.70423266 | 0.481287895 | 0.883631339 |
| 0.220979617 | -0.704220728 | 0.481295324 | 0.883631339 |
| 0.835766693 | -0.704205152 | 0.481305023 | 0.883631339 |
| 0.26936465 | -0.704101875 | 0.481369333 | 0.883654068 |
| 2.044434532 | -0.704057536 | 0.481396943 | 0.883654068 |
| 0.222881298 | 0.704029977 | 0.481414105 | 0.883654068 |
| 1.525564043 | 0.7040222 | 0.481418948 | 0.883654068 |
| 0.632374931 | -0.70401076 | 0.481426073 | 0.883654068 |
| 1.650577637 | -0.7039448 | 0.48146715 | 0.883672046 |
| 0.22787667 | -0.703925234 | 0.481479336 | 0.883672046 |
| 1.193139066 | 0.703824733 | 0.481541929 | 0.883722823 |
| 0.458144641 | 0.703811015 | 0.481550473 | 0.883722823 |
| 1.195734699 | 0.703703846 | 0.481617225 | 0.883801536 |
| 0.155131603 | -0.703648053 | 0.481651978 | 0.883801536 |
| 0.444988905 | -0.703637459 | 0.481658577 | 0.883801536 |
| 0.339615804 | 0.703515974 | 0.481734255 | 0.883873974 |
| 1.1761384 | 0.703504292 | 0.481741533 | 0.883873974 |
| 1.309474548 | 0.70329318 | 0.48187306 | 0.884075398 |
| 2.610673691 | -0.703213758 | 0.481922547 | 0.884126293 |
| 0.330750603 | -0.70316818 | 0.481950947 | 0.884138501 |
| 0.408256222 | 0.703024641 | 0.482040393 | 0.884245058 |
| 2.022356295 | 0.702972708 | 0.482072758 | 0.884245058 |
| 2.611921396 | 0.702963514 | 0.482078487 | 0.884245058 |
| 1.190754642 | -0.702914282 | 0.48210917 | 0.884245058 |
| 1.029531459 | 0.702900477 | 0.482117774 | 0.884245058 |
| 0.504151296 | 0.702850319 | 0.482149035 | 0.884262504 |
| 0.116912206 | 0.702748613 | 0.482212426 | 0.884338874 |
| 1.599520414 | 0.702695362 | 0.482245619 | 0.884359856 |
| 0.322204231 | 0.702658468 | 0.482268616 | 0.884362141 |
| 0.807024301 | -0.702446833 | 0.482400547 | 0.884524488 |
| 0.293550256 | -0.702446654 | 0.482400659 | 0.884524488 |
| 0.410080247 | 0.702390373 | 0.482435747 | 0.884548934 |
| 0.424073668 | 0.702327376 | 0.482475024 | 0.884581058 |
| 0.616178168 | -0.702191295 | 0.482559874 | 0.884696729 |
| 0.154477053 | -0.702144764 | 0.482588888 | 0.884710029 |
| 0.309428359 | 0.702095869 | 0.482619378 | 0.884711599 |
| 2.099271692 | -0.702073601 | 0.482633264 | 0.884711599 |
| 0.520965749 | -0.701974536 | 0.482695044 | 0.884784956 |
| 0.257200399 | 0.701901064 | 0.482740865 | 0.884829055 |
| 0.583445603 | -0.701825315 | 0.48278811 | 0.884858237 |

| | | | |
|---|---|---|---|
| 3.231304618 | 0.701798095 | 0.482805087 | 0.884858237 |
| 0.427227386 | -0.701745787 | 0.482837713 | 0.884858237 |
| 0.533053021 | -0.701735965 | 0.48284384 | 0.884858237 |
| 1.264486097 | -0.701628239 | 0.482911036 | 0.884941494 |
| 0.166343329 | 0.701567205 | 0.48294911 | 0.884942123 |
| 1.103386723 | -0.701557905 | 0.482954911 | 0.884942123 |
| 0.349570511 | -0.701474566 | 0.483006902 | 0.884997504 |
| 1.081585026 | -0.701400184 | 0.483053307 | 0.885005689 |
| 0.793602212 | 0.701397626 | 0.483054903 | 0.885005689 |
| 0.477595595 | -0.70135595 | 0.483080905 | 0.885006368 |
| 1.702063998 | 0.701313326 | 0.483107499 | 0.885006368 |
| 3.237471255 | -0.701251296 | 0.483146203 | 0.885006368 |
| 0.2048906 | -0.701228659 | 0.483160327 | 0.885006368 |
| 1.173514414 | -0.701222598 | 0.483164109 | 0.885006368 |
| 1.668404352 | -0.701152178 | 0.48320805 | 0.885046982 |
| 1.585766906 | -0.701082589 | 0.483251475 | 0.885086648 |
| 0.381886481 | 0.701024855 | 0.483287504 | 0.885091392 |
| 0.370419664 | 0.701008671 | 0.483297604 | 0.885091392 |
| 0.470087432 | -0.700775324 | 0.48344324 | 0.885315501 |
| 0.698356052 | -0.7007186 | 0.483478646 | 0.885315501 |
| 0.411680094 | -0.700707937 | 0.483485301 | 0.885315501 |
| 0.237672339 | 0.7005838 | 0.483562791 | 0.885417517 |
| 3.234921274 | -0.700424132 | 0.48366247 | 0.88555616 |
| 0.135831561 | 0.700392736 | 0.483682071 | 0.88555616 |
| 0.360270991 | 0.700355665 | 0.483705216 | 0.885558658 |
| 0.742243957 | -0.700214068 | 0.483793627 | 0.885666757 |
| 0.638527814 | -0.700191326 | 0.483807828 | 0.885666757 |
| 0.434737792 | -0.700059559 | 0.48389011 | 0.885749139 |
| 3.237247377 | -0.700049485 | 0.483896401 | 0.885749139 |
| 0.560524364 | 0.69997812 | 0.483940969 | 0.8857816 |
| 0.624459487 | -0.699951318 | 0.483957707 | 0.8857816 |
| 2.55555985 | 0.699794519 | 0.484055638 | 0.885798233 |
| 0.174730104 | -0.699772555 | 0.484069357 | 0.885798233 |
| 0.205301197 | 0.699755503 | 0.484080008 | 0.885798233 |
| 2.70396248 | 0.699744472 | 0.484086898 | 0.885798233 |
| 0.979282722 | 0.699708269 | 0.484109511 | 0.885798233 |
| 0.364423752 | -0.699702875 | 0.48411288 | 0.885798233 |
| 2.096023543 | 0.699692597 | 0.484119301 | 0.885798233 |
| 0.385131765 | -0.699600523 | 0.484176816 | 0.885828468 |
| 0.351965675 | 0.699572681 | 0.484194208 | 0.885828468 |
| 0.194548599 | 0.69956151 | 0.484201187 | 0.885828468 |
| 0.088423343 | -0.699514411 | 0.48423061 | 0.885842436 |
| 0.340497929 | -0.699282012 | 0.484375806 | 0.886033441 |
| 0.376960612 | -0.699277534 | 0.484378604 | 0.886033441 |
| 0.344324779 | -0.69911476 | 0.484480315 | 0.886115254 |

| | | | |
|---|---|---|---|
| 0.113076114 | 0.699102751 | 0.48448782 | 0.886115254 |
| 0.239653192 | -0.699101321 | 0.484488713 | 0.886115254 |
| 0.186759899 | -0.699003966 | 0.484549552 | 0.886160459 |
| 1.124412193 | -0.698962139 | 0.484575692 | 0.886160459 |
| 1.033333866 | 0.698957141 | 0.484578816 | 0.886160459 |
| 0.094520968 | -0.698921776 | 0.484600918 | 0.88616102 |
| 3.237192163 | 0.69885079 | 0.484645284 | 0.886164581 |
| 0.354754356 | 0.698799042 | 0.484677628 | 0.886164581 |
| 0.492188371 | 0.698753237 | 0.484706258 | 0.886164581 |
| 0.166417134 | 0.698735111 | 0.484717587 | 0.886164581 |
| 1.035946509 | -0.698697487 | 0.484741105 | 0.886164581 |
| 0.128902886 | 0.698694532 | 0.484742952 | 0.886164581 |
| 1.590776737 | -0.698669636 | 0.484758514 | 0.886164581 |
| 1.222364311 | 0.698639695 | 0.48477723 | 0.886164581 |
| 0.093413167 | -0.698516482 | 0.484854254 | 0.886265534 |
| 0.350758345 | -0.698438521 | 0.484902993 | 0.886314776 |
| 1.643547434 | -0.698333194 | 0.484968845 | 0.886358885 |
| 2.086297409 | 0.698311428 | 0.484982454 | 0.886358885 |
| 0.14074035 | -0.69829532 | 0.484992526 | 0.886358885 |
| 1.516667129 | -0.698251021 | 0.485020224 | 0.886369664 |
| 0.478414826 | 0.698169661 | 0.485071098 | 0.886413804 |
| 3.235494798 | -0.698142661 | 0.485087981 | 0.886413804 |
| 0.464184728 | 0.698107142 | 0.485110192 | 0.886414552 |
| 0.560918134 | -0.698058386 | 0.485140682 | 0.88641942 |
| 0.311309078 | 0.698033154 | 0.48515646 | 0.88641942 |
| 0.166052283 | -0.697985301 | 0.485186387 | 0.886434264 |
| 2.659488764 | -0.697747493 | 0.485335121 | 0.886641102 |
| 0.3602473 | 0.697734556 | 0.485343213 | 0.886641102 |
| 0.320373318 | 0.697662746 | 0.485388131 | 0.886645427 |
| 0.186775124 | 0.697641606 | 0.485401355 | 0.886645427 |
| 0.494344014 | 0.697560045 | 0.485452376 | 0.886645427 |
| 0.321662866 | 0.697552332 | 0.485457201 | 0.886645427 |
| 3.239727812 | -0.697540447 | 0.485464636 | 0.886645427 |
| 0.522502566 | -0.697469734 | 0.485508874 | 0.886645427 |
| 2.64850731 | 0.697463711 | 0.485512642 | 0.886645427 |
| 1.061756886 | 0.697417603 | 0.485541489 | 0.886645427 |
| 0.614442618 | 0.697417029 | 0.485541847 | 0.886645427 |
| 0.430889715 | -0.697319301 | 0.485602992 | 0.8866726 |
| 0.656357313 | 0.697318397 | 0.485603558 | 0.8866726 |
| 0.439479659 | -0.697288678 | 0.485622152 | 0.8866726 |
| 0.214633694 | -0.697134179 | 0.485718826 | 0.886809288 |
| 0.131925529 | 0.697050955 | 0.485770906 | 0.886846609 |
| 3.232642922 | 0.697031081 | 0.485783343 | 0.886846609 |
| 3.236315795 | -0.696996947 | 0.485804704 | 0.886846609 |
| 0.236012971 | 0.696843805 | 0.485900549 | 0.886978543 |

| | | | |
|---|---|---|---|
| 0.623157339 | 0.696811757 | 0.485920608 | 0.886978543 |
| 0.45210776 | 0.696693795 | 0.485994443 | 0.88702214 |
| 2.648976342 | 0.696653314 | 0.486019783 | 0.88702214 |
| 2.648976342 | 0.696653314 | 0.486019783 | 0.88702214 |
| 2.102454129 | -0.696634182 | 0.486031758 | 0.88702214 |
| 0.175213882 | -0.696560772 | 0.486077712 | 0.887066189 |
| 0.326208817 | 0.696478557 | 0.486129181 | 0.887120299 |
| 0.146136268 | 0.696434932 | 0.486156493 | 0.887130322 |
| 0.289468293 | -0.696275067 | 0.486256584 | 0.887165284 |
| 0.487097101 | -0.696256904 | 0.486267957 | 0.887165284 |
| 0.203183508 | 0.696250718 | 0.48627183 | 0.887165284 |
| 0.097108625 | 0.696242793 | 0.486276793 | 0.887165284 |
| 0.614506358 | 0.696230078 | 0.486284754 | 0.887165284 |
| 0.49079339 | -0.696121824 | 0.48635254 | 0.88724914 |
| 2.594926595 | -0.695988187 | 0.486436227 | 0.887361995 |
| 2.037868233 | 0.695941322 | 0.486465578 | 0.887375722 |
| 1.074096899 | 0.695825236 | 0.486538283 | 0.887468529 |
| 0.46106264 | 0.695749182 | 0.486585919 | 0.8874891 |
| 0.465417991 | -0.695737531 | 0.486593217 | 0.8874891 |
| 0.307939031 | 0.695669962 | 0.486635541 | 0.887504055 |
| 0.532506935 | 0.695625891 | 0.486663147 | 0.887504055 |
| 0.312768367 | 0.695590297 | 0.486685444 | 0.887504055 |
| 0.257142503 | 0.695585051 | 0.486688731 | 0.887504055 |
| 0.413519291 | -0.695533742 | 0.486720873 | 0.887522862 |
| 0.435152102 | 0.695472542 | 0.486759213 | 0.887552969 |
| 0.518026289 | -0.695434256 | 0.486783199 | 0.887556899 |
| 0.604311426 | -0.695372729 | 0.486821746 | 0.887561071 |
| 0.13617866 | -0.695336095 | 0.486844699 | 0.887561071 |
| 1.544650496 | -0.695326075 | 0.486850977 | 0.887561071 |
| 0.399952364 | -0.695216199 | 0.486919822 | 0.887646779 |
| 0.535533824 | -0.695060904 | 0.487017135 | 0.887784373 |
| 0.557853119 | 0.695022826 | 0.487040997 | 0.887788068 |
| 2.067287472 | 0.694927237 | 0.487100902 | 0.88785746 |
| 0.313037903 | 0.694887445 | 0.487125841 | 0.887863113 |
| 0.294750756 | 0.694809029 | 0.487174989 | 0.88788177 |
| 0.163288411 | 0.694771031 | 0.487198805 | 0.88788177 |
| 2.101783151 | 0.694765342 | 0.487202371 | 0.88788177 |
| 0.109053278 | 0.694731746 | 0.487223429 | 0.88788177 |
| 0.50248934 | -0.694682003 | 0.487254609 | 0.887898794 |
| 0.125232743 | -0.694607001 | 0.487301624 | 0.887901538 |
| 0.909829945 | 0.694573831 | 0.487322417 | 0.887901538 |
| 0.223465655 | -0.694486217 | 0.487377341 | 0.887901538 |
| 2.64414744 | -0.694421421 | 0.487417964 | 0.887901538 |
| 3.228553456 | 0.694410258 | 0.487424962 | 0.887901538 |
| 0.241999455 | 0.694374955 | 0.487447096 | 0.887901538 |

| | | | |
| --- | --- | --- | --- |
| 0.504537011 | -0.694358 | 0.487457726 | 0.887901538 |
| 0.504537011 | -0.694358 | 0.487457726 | 0.887901538 |
| 0.421487076 | 0.694337755 | 0.487470419 | 0.887901538 |
| 0.299435126 | -0.694331249 | 0.487474498 | 0.887901538 |
| 0.307981147 | 0.69428124 | 0.487505854 | 0.887917548 |
| 1.198218799 | -0.694218817 | 0.487544994 | 0.887917548 |
| 0.237830222 | -0.694200517 | 0.487556468 | 0.887917548 |
| 0.630642468 | 0.694147319 | 0.487589826 | 0.887917548 |
| 0.633187373 | -0.694127617 | 0.48760218 | 0.887917548 |
| 0.474127987 | 0.694067149 | 0.487640099 | 0.887917548 |
| 0.551661529 | -0.694010962 | 0.487675334 | 0.887917548 |
| 0.34556123 | 0.694005093 | 0.487679015 | 0.887917548 |
| 0.111095474 | 0.694003784 | 0.487679836 | 0.887917548 |
| 0.234258283 | -0.693879158 | 0.487757995 | 0.888020087 |
| 0.521294237 | -0.6937925 | 0.487812346 | 0.888079272 |
| 3.23834942 | 0.693724515 | 0.487854989 | 0.888117138 |
| 0.444302803 | -0.693586335 | 0.487941666 | 0.888235158 |
| 2.624468839 | 0.69341805 | 0.488047238 | 0.888246552 |
| 0.108975862 | -0.693414979 | 0.488049164 | 0.888246552 |
| 2.193745137 | 0.693409514 | 0.488052593 | 0.888246552 |
| 3.229022228 | 0.69338781 | 0.48806621 | 0.888246552 |
| 1.54388116 | -0.693362589 | 0.488082034 | 0.888246552 |
| 0.516177604 | -0.693359023 | 0.488084271 | 0.888246552 |
| 0.22227767 | -0.693276371 | 0.488136129 | 0.888246552 |
| 2.600578358 | -0.69326642 | 0.488142373 | 0.888246552 |
| 0.120885738 | 0.693241726 | 0.488157867 | 0.888246552 |
| 0.660648518 | -0.693228137 | 0.488166393 | 0.888246552 |
| 0.254572998 | -0.693059989 | 0.488271905 | 0.888338837 |
| 3.232168861 | -0.693048655 | 0.488279018 | 0.888338837 |
| 2.610989049 | -0.693017022 | 0.488298869 | 0.888338837 |
| 0.595302041 | -0.693008037 | 0.488304508 | 0.888338837 |
| 0.175015578 | -0.692901673 | 0.48837126 | 0.888420523 |
| 0.239299923 | 0.6928409 | 0.488409402 | 0.888450157 |
| 0.901934792 | -0.6926814 | 0.488509514 | 0.888573096 |
| 1.498549316 | 0.692663588 | 0.488520695 | 0.888573096 |
| 1.634000535 | 0.692603 | 0.488558727 | 0.88860252 |
| 2.030058627 | -0.692474686 | 0.488639278 | 0.888709271 |
| 0.154313506 | 0.692399287 | 0.488686613 | 0.888712527 |
| 1.105305361 | 0.692332893 | 0.488728298 | 0.888712527 |
| 2.622862221 | -0.692284833 | 0.488758473 | 0.888712527 |
| 0.389611838 | -0.69228344 | 0.488759347 | 0.888712527 |
| 3.236843499 | 0.692229565 | 0.488793175 | 0.888712527 |
| 3.236843499 | 0.692229565 | 0.488793175 | 0.888712527 |
| 2.083952847 | -0.692220895 | 0.488798619 | 0.888712527 |
| 0.112430442 | 0.692193319 | 0.488815934 | 0.888712527 |

| | | | |
| --- | --- | --- | --- |
| 0.439087529 | 0.692090594 | 0.488880438 | 0.888781483 |
| 0.728872023 | -0.692046139 | 0.488908354 | 0.888781483 |
| 0.828788967 | -0.692028484 | 0.488919441 | 0.888781483 |
| 0.290010525 | 0.691958549 | 0.48896336 | 0.888802777 |
| 0.614160481 | -0.691940212 | 0.488974876 | 0.888802777 |
| 0.30593101 | -0.691879161 | 0.489013219 | 0.888832735 |
| 0.259326255 | 0.691749035 | 0.489094947 | 0.888857868 |
| 3.246850563 | -0.691737181 | 0.489102393 | 0.888857868 |
| 0.52453322 | -0.691655147 | 0.489153921 | 0.888857868 |
| 0.38610883 | -0.691541289 | 0.489225443 | 0.888857868 |
| 2.643895985 | 0.691523587 | 0.489236563 | 0.888857868 |
| 0.850297007 | -0.691506684 | 0.489247182 | 0.888857868 |
| 3.235900098 | -0.691445411 | 0.489285675 | 0.888857868 |
| 2.057835982 | -0.691440173 | 0.489288965 | 0.888857868 |
| 0.177190175 | 0.691421415 | 0.48930075 | 0.888857868 |
| 0.065464528 | 0.691404727 | 0.489311234 | 0.888857868 |
| 0.450669913 | 0.691404402 | 0.489311438 | 0.888857868 |
| 0.175940116 | -0.69139029 | 0.489320304 | 0.888857868 |
| 0.485709058 | 0.69136724 | 0.489334786 | 0.888857868 |
| 0.236824168 | -0.691349942 | 0.489345654 | 0.888857868 |
| 3.229145337 | 0.691295072 | 0.489380128 | 0.888857868 |
| 1.124828766 | -0.69128563 | 0.489386061 | 0.888857868 |
| 0.371871158 | -0.691265518 | 0.489398697 | 0.888857868 |
| 0.224329969 | -0.691100715 | 0.489502251 | 0.889006233 |
| 0.51163613 | -0.691052134 | 0.489532779 | 0.889021964 |
| 1.526366821 | -0.690926966 | 0.489611439 | 0.889103502 |
| 0.557763863 | -0.690911095 | 0.489621413 | 0.889103502 |
| 0.23532439 | -0.690793946 | 0.489695041 | 0.889134061 |
| 0.627149728 | 0.69079178 | 0.489696402 | 0.889134061 |
| 3.235089071 | -0.690721462 | 0.489740599 | 0.889134061 |
| 2.602401264 | 0.690714456 | 0.489745003 | 0.889134061 |
| 0.381268772 | -0.690710349 | 0.489747585 | 0.889134061 |
| 0.516778577 | -0.690647328 | 0.489787197 | 0.889166274 |
| 0.197181063 | -0.690493071 | 0.489884166 | 0.889302604 |
| 2.564403154 | -0.690443476 | 0.489915344 | 0.889303972 |
| 1.632437302 | -0.690357834 | 0.489969187 | 0.889303972 |
| 0.236361044 | 0.69035447 | 0.489971302 | 0.889303972 |
| 0.557219669 | -0.690299633 | 0.490005778 | 0.889303972 |
| 0.457874429 | 0.690291334 | 0.490010996 | 0.889303972 |
| 3.238014099 | -0.690275401 | 0.490021014 | 0.889303972 |
| 0.166355928 | 0.690248339 | 0.490038029 | 0.889303972 |
| 1.999833684 | -0.690197131 | 0.490070227 | 0.88932271 |
| 1.062171832 | -0.689982978 | 0.490204892 | 0.889438492 |
| 1.257864485 | -0.689964078 | 0.490216778 | 0.889438492 |
| 2.06841286 | -0.689924985 | 0.490241363 | 0.889438492 |

| | | | |
|---|---|---|---|
| 0.121890882 | -0.689922992 | 0.490242616 | 0.889438492 |
| 2.038889555 | -0.689914392 | 0.490248024 | 0.889438492 |
| 0.132004115 | 0.689836528 | 0.490296995 | 0.889438492 |
| 0.153527858 | -0.6898162 | 0.490309779 | 0.889438492 |
| 2.572862723 | -0.68973035 | 0.490363776 | 0.889438492 |
| 0.367075586 | -0.689717889 | 0.490371614 | 0.889438492 |
| 2.11107964 | -0.689715009 | 0.490373425 | 0.889438492 |
| 0.979967615 | -0.689713034 | 0.490374668 | 0.889438492 |
| 1.14335236 | 0.689394164 | 0.490575255 | 0.889615367 |
| 0.413558451 | 0.689358307 | 0.490597814 | 0.889615367 |
| 0.601251433 | 0.689331767 | 0.490614512 | 0.889615367 |
| 0.296834406 | 0.689302692 | 0.490632804 | 0.889615367 |
| 0.822719318 | 0.689266605 | 0.490655509 | 0.889615367 |
| 0.51445006 | 0.689248607 | 0.490666833 | 0.889615367 |
| 1.629729314 | -0.68923731 | 0.490673941 | 0.889615367 |
| 2.0812903 | -0.689229359 | 0.490678944 | 0.889615367 |
| 2.071458344 | -0.689179504 | 0.490710313 | 0.889615367 |
| 0.641411799 | 0.689176753 | 0.490712044 | 0.889615367 |
| 0.388767283 | 0.689175442 | 0.490712869 | 0.889615367 |
| 0.133349478 | -0.689060413 | 0.490785251 | 0.889638456 |
| 1.305294471 | -0.688957202 | 0.4908502 | 0.889638456 |
| 0.075568401 | 0.688941648 | 0.490859989 | 0.889638456 |
| 0.23401064 | 0.688937195 | 0.490862792 | 0.889638456 |
| 0.229771335 | 0.688923688 | 0.490871292 | 0.889638456 |
| 0.120350254 | 0.688908456 | 0.490880878 | 0.889638456 |
| 0.299105511 | -0.688904697 | 0.490883243 | 0.889638456 |
| 0.451483835 | -0.688872782 | 0.490903329 | 0.889638456 |
| 1.48118013 | 0.688842266 | 0.490922534 | 0.889638456 |
| 1.038301832 | 0.688727392 | 0.490994835 | 0.889729821 |
| 0.388085811 | -0.688686689 | 0.491020455 | 0.889736592 |
| 0.386359565 | 0.688630689 | 0.491055704 | 0.88973956 |
| 0.556289976 | -0.688559929 | 0.491100245 | 0.88973956 |
| 1.138310071 | -0.68854336 | 0.491110675 | 0.88973956 |
| 0.563834975 | -0.688512016 | 0.491130406 | 0.88973956 |
| 0.563192441 | 0.688510262 | 0.49113151 | 0.88973956 |
| 0.114504766 | 0.6884323 | 0.491180589 | 0.889749253 |
| 1.551167765 | 0.688432238 | 0.491180628 | 0.889749253 |
| 0.336402722 | -0.688357178 | 0.491227883 | 0.889766645 |
| 0.185151176 | 0.688315815 | 0.491253925 | 0.889766645 |
| 1.111528902 | -0.688294247 | 0.491267504 | 0.889766645 |
| 2.586261696 | 0.68824319 | 0.49129965 | 0.889766645 |
| 2.586261696 | 0.68824319 | 0.49129965 | 0.889766645 |
| 0.396531784 | 0.688124613 | 0.491374312 | 0.889862223 |
| 0.27572677 | -0.688066786 | 0.491410725 | 0.88987266 |
| 0.554672394 | -0.688045946 | 0.491423849 | 0.88987266 |

| | | | |
|---|---|---|---|
| 3.22903472 | -0.687956157 | 0.491480391 | 0.889921704 |
| 0.439684808 | 0.687933422 | 0.491494709 | 0.889921704 |
| 1.524305146 | -0.687759193 | 0.491604438 | 0.89004864 |
| 0.340803893 | 0.687695815 | 0.491644356 | 0.89004864 |
| 0.10442038 | 0.687604402 | 0.491701935 | 0.89004864 |
| 1.540164869 | -0.687600242 | 0.491704556 | 0.89004864 |
| 0.159724142 | -0.687592272 | 0.491709576 | 0.89004864 |
| 0.274643144 | 0.687581775 | 0.491716188 | 0.89004864 |
| 0.317174516 | 0.687578816 | 0.491718052 | 0.89004864 |
| 2.027296535 | -0.687436653 | 0.491807607 | 0.890061378 |
| 0.262503063 | 0.687417394 | 0.49181974 | 0.890061378 |
| 0.304644274 | 0.687416534 | 0.491820281 | 0.890061378 |
| 0.449275827 | 0.687384291 | 0.491840594 | 0.890061378 |
| 0.946807824 | 0.687353122 | 0.491860231 | 0.890061378 |
| 0.319308104 | -0.687351234 | 0.491861421 | 0.890061378 |
| 1.153384679 | 0.687324395 | 0.491878329 | 0.890061378 |
| 0.19471335 | -0.687276116 | 0.491908747 | 0.890076805 |
| 0.308500341 | 0.687218285 | 0.491945183 | 0.890102029 |
| 1.560899642 | 0.687173418 | 0.491973453 | 0.890102029 |
| 0.323183261 | -0.687149754 | 0.491988364 | 0.890102029 |
| 2.601982366 | -0.687080714 | 0.492031867 | 0.890141125 |
| 0.646653531 | -0.68701633 | 0.492072438 | 0.890159919 |
| 3.244818041 | -0.686953035 | 0.492112325 | 0.890159919 |
| 3.228994312 | 0.686937769 | 0.492121945 | 0.890159919 |
| 1.597986329 | 0.686925256 | 0.492129831 | 0.890159919 |
| 3.240875022 | -0.686813186 | 0.492200459 | 0.89023189 |
| 0.157716211 | -0.686770697 | 0.492227238 | 0.89023189 |
| 0.419588017 | 0.686757894 | 0.492235307 | 0.89023189 |
| 0.791535659 | -0.686680611 | 0.492284018 | 0.890280384 |
| 3.233162342 | -0.686623239 | 0.49232018 | 0.890306181 |
| 0.410201965 | -0.686551287 | 0.492365535 | 0.890313803 |
| 0.683633816 | -0.686530812 | 0.492378441 | 0.890313803 |
| 0.553142532 | -0.686512337 | 0.492390087 | 0.890313803 |
| 0.345259431 | -0.686443261 | 0.492433632 | 0.890352942 |
| 1.592219561 | -0.686403799 | 0.49245851 | 0.890358328 |
| 0.826212318 | -0.686334174 | 0.492502403 | 0.890398093 |
| 1.159724766 | -0.686166538 | 0.492608096 | 0.890549577 |
| 0.517527057 | -0.686086936 | 0.492658288 | 0.890600715 |
| 0.568102781 | -0.685958068 | 0.492739551 | 0.890682624 |
| 0.213073052 | -0.685928369 | 0.49275828 | 0.890682624 |
| 0.638493515 | -0.685899064 | 0.492776761 | 0.890682624 |
| 0.581303512 | 0.685876128 | 0.492791225 | 0.890682624 |
| 0.743295378 | 0.685806334 | 0.492835241 | 0.890722584 |
| 0.320321218 | -0.685717797 | 0.492891082 | 0.890772969 |
| 0.508408316 | -0.685683402 | 0.492912775 | 0.890772969 |

| | | | |
|---|---|---|---|
| 1.585454846 | -0.685657923 | 0.492928846 | 0.890772969 |
| 2.519407898 | 0.685568199 | 0.492985441 | 0.890835647 |
| 2.58510425 | 0.685493679 | 0.493032448 | 0.890859447 |
| 1.134351285 | 0.685477849 | 0.493042434 | 0.890859447 |
| 0.150123956 | 0.685397958 | 0.493092832 | 0.890882218 |
| 0.072901805 | 0.685388404 | 0.49309886 | 0.890882218 |
| 0.447444177 | 0.685322656 | 0.493140338 | 0.890917569 |
| 0.314101166 | 0.685280595 | 0.493166874 | 0.890925067 |
| 0.401169536 | 0.685246613 | 0.493188314 | 0.890925067 |
| 0.195606822 | -0.68521066 | 0.493210998 | 0.89092646 |
| 0.183107947 | -0.685138483 | 0.493256538 | 0.890938637 |
| 0.182819821 | -0.685130516 | 0.493261565 | 0.890938637 |
| 0.328735394 | -0.684760538 | 0.493495041 | 0.891320748 |
| 0.728895117 | -0.68467627 | 0.493548227 | 0.891323083 |
| 0.266756417 | 0.684658117 | 0.493559684 | 0.891323083 |
| 0.432971482 | -0.684654289 | 0.493562101 | 0.891323083 |
| 0.271151605 | -0.684593615 | 0.493600397 | 0.891352651 |
| 1.01977823 | 0.68445821 | 0.493685869 | 0.891437241 |
| 1.061079027 | 0.684441062 | 0.493696694 | 0.891437241 |
| 1.282384949 | 0.684415207 | 0.493713016 | 0.891437241 |
| 1.252061386 | 0.684368307 | 0.493742624 | 0.891451112 |
| 0.655218951 | -0.684239113 | 0.493824188 | 0.89153908 |
| 1.666474678 | -0.684221669 | 0.493835201 | 0.89153908 |
| 0.42070895 | 0.684093365 | 0.493916211 | 0.891627016 |
| 0.534101844 | -0.684075059 | 0.49392777 | 0.891627016 |
| 0.650934097 | -0.684034573 | 0.493953334 | 0.891628878 |
| 0.413520201 | 0.684003966 | 0.493972662 | 0.891628878 |
| 0.664620711 | 0.683754656 | 0.494130104 | 0.891873469 |
| 0.262080312 | 0.68359491 | 0.494231 | 0.892015981 |
| 2.066046009 | -0.683536434 | 0.494267936 | 0.892043046 |
| 0.434689708 | 0.683451726 | 0.494321444 | 0.892044232 |
| 2.616007701 | -0.683388878 | 0.494361146 | 0.892044232 |
| 0.605788203 | -0.683385285 | 0.494363416 | 0.892044232 |
| 1.027912248 | 0.68335639 | 0.49438167 | 0.892044232 |
| 3.233514066 | 0.683297942 | 0.494418594 | 0.892044232 |
| 0.560749049 | -0.683246771 | 0.494450923 | 0.892044232 |
| 0.128459951 | 0.683222291 | 0.494466389 | 0.892044232 |
| 1.608162737 | 0.683193573 | 0.494484533 | 0.892044232 |
| 0.189742169 | 0.683173373 | 0.494497296 | 0.892044232 |
| 0.482619585 | 0.683151753 | 0.494510956 | 0.892044232 |
| 0.130009689 | -0.683109341 | 0.494537753 | 0.892044232 |
| 1.300779533 | -0.683094542 | 0.494547104 | 0.892044232 |
| 0.722997676 | -0.68308392 | 0.494553816 | 0.892044232 |
| 1.089568363 | -0.682932279 | 0.494649636 | 0.892159162 |
| 0.337743532 | -0.682913632 | 0.49466142 | 0.892159162 |

| | | | |
|---|---|---|---|
| 0.963553812 | 0.682860868 | 0.494694763 | 0.892179723 |
| 1.091788038 | -0.682697618 | 0.494797935 | 0.89228853 |
| 1.020637799 | 0.682695954 | 0.494798987 | 0.89228853 |
| 0.298267768 | 0.6825806 | 0.494871896 | 0.89233987 |
| 0.80169319 | -0.682580584 | 0.494871907 | 0.89233987 |
| 0.562087317 | 0.68252252 | 0.494908608 | 0.89233987 |
| 0.470646595 | -0.682512018 | 0.494915246 | 0.89233987 |
| 1.187235447 | -0.68246328 | 0.494946054 | 0.892355845 |
| 0.309079756 | 0.682381708 | 0.494997619 | 0.892357825 |
| 1.20655659 | -0.682355353 | 0.49501428 | 0.892357825 |
| 2.064349172 | -0.682328945 | 0.495030974 | 0.892357825 |
| 0.550117355 | 0.682320856 | 0.495036088 | 0.892357825 |
| 0.97083933 | 0.682270714 | 0.495067788 | 0.892357825 |
| 0.18850593 | 0.682219044 | 0.495100455 | 0.892357825 |
| 0.536131255 | -0.682186119 | 0.495121271 | 0.892357825 |
| 1.239751142 | 0.682183802 | 0.495122735 | 0.892357825 |
| 0.234165275 | -0.68212145 | 0.495162158 | 0.892382404 |
| 0.153580357 | 0.682059025 | 0.495201628 | 0.892382404 |
| 0.080081736 | 0.68201516 | 0.495229365 | 0.892382404 |
| 0.254560936 | 0.682005479 | 0.495235486 | 0.892382404 |
| 0.253421431 | -0.68198867 | 0.495246115 | 0.892382404 |
| 0.180733632 | 0.681941746 | 0.495275787 | 0.892396319 |
| 0.322180419 | -0.681833275 | 0.495344381 | 0.892448255 |
| 3.236885721 | 0.681795843 | 0.495368053 | 0.892448255 |
| 0.451035304 | -0.681753908 | 0.495394574 | 0.892448255 |
| 2.63771098 | -0.681727864 | 0.495411045 | 0.892448255 |
| 0.324683445 | -0.68172262 | 0.495414362 | 0.892448255 |
| 1.582283465 | 0.681586047 | 0.49550074 | 0.892533784 |
| 2.649509267 | -0.681578134 | 0.495505745 | 0.892533784 |
| 1.270702332 | 0.681488219 | 0.495562619 | 0.892572349 |
| 1.048008567 | 0.68146227 | 0.495579033 | 0.892572349 |
| 0.400624297 | 0.681417656 | 0.495607254 | 0.892572349 |
| 0.424363138 | -0.681405462 | 0.495614967 | 0.892572349 |
| 0.096775692 | 0.681278579 | 0.495695235 | 0.892647061 |
| 0.370001476 | -0.681270473 | 0.495700363 | 0.892647061 |
| 0.720453641 | -0.681163171 | 0.495768249 | 0.892683668 |
| 0.264817655 | -0.681105628 | 0.495804656 | 0.892683668 |
| 1.5963784 | 0.681094446 | 0.495811731 | 0.892683668 |
| 0.278211767 | -0.681057109 | 0.495835355 | 0.892683668 |
| 0.212858167 | 0.680997234 | 0.495873241 | 0.892683668 |
| 0.251021021 | 0.68098468 | 0.495881185 | 0.892683668 |
| 0.58860553 | 0.680981016 | 0.495883503 | 0.892683668 |
| 0.28553019 | 0.680934155 | 0.495913155 | 0.892683668 |
| 1.586592569 | -0.680888209 | 0.495942229 | 0.892683668 |
| 0.8086515 | -0.68087354 | 0.495951512 | 0.892683668 |

| | | | |
|---|---|---|---|
| 0.818996097 | -0.680856641 | 0.495962206 | 0.892683668 |
| 0.258823062 | 0.680675516 | 0.496076832 | 0.892815883 |
| 0.645131739 | -0.680671172 | 0.496079581 | 0.892815883 |
| 1.614534673 | 0.680563494 | 0.496147733 | 0.892827537 |
| 0.958218694 | -0.680544498 | 0.496159756 | 0.892827537 |
| 0.582677028 | -0.680537662 | 0.496164083 | 0.892827537 |
| 0.452343582 | -0.680522161 | 0.496173894 | 0.892827537 |
| 0.404180006 | 0.680278848 | 0.496327915 | 0.893008814 |
| 0.318901687 | -0.680266242 | 0.496335896 | 0.893008814 |
| 0.534513778 | 0.680242748 | 0.496350769 | 0.893008814 |
| 1.145122199 | 0.680224231 | 0.496362492 | 0.893008814 |
| 0.481787679 | -0.680098827 | 0.496441887 | 0.893112135 |
| 2.624943585 | 0.679990531 | 0.496510456 | 0.893134954 |
| 3.23918793 | -0.679964199 | 0.49652713 | 0.893134954 |
| 0.938562478 | 0.67991867 | 0.496555959 | 0.893134954 |
| 0.221145718 | -0.679858197 | 0.496594253 | 0.893134954 |
| 0.103586978 | -0.679818287 | 0.496619526 | 0.893134954 |
| 1.585201698 | -0.67978891 | 0.49663813 | 0.893134954 |
| 0.601791432 | -0.679772377 | 0.4966486 | 0.893134954 |
| 1.262977025 | 0.679689235 | 0.496701253 | 0.893134954 |
| 2.056899656 | -0.679662173 | 0.496718393 | 0.893134954 |
| 3.237831292 | -0.679646526 | 0.496728303 | 0.893134954 |
| 0.474430359 | -0.679644648 | 0.496729492 | 0.893134954 |
| 0.45443499 | -0.679641489 | 0.496731493 | 0.893134954 |
| 0.177619219 | 0.679627831 | 0.496740143 | 0.893134954 |
| 0.783015214 | 0.679543265 | 0.496793704 | 0.893191758 |
| 0.177273182 | -0.679396441 | 0.496886704 | 0.893319462 |
| 0.259739479 | -0.679326567 | 0.496930967 | 0.893348744 |
| 0.133453975 | 0.679301358 | 0.496946936 | 0.893348744 |
| 0.140037196 | -0.679202836 | 0.497009351 | 0.893421442 |
| 0.461399995 | 0.679059837 | 0.497099949 | 0.893496231 |
| 1.031605215 | -0.679041483 | 0.497111578 | 0.893496231 |
| 0.238905664 | -0.679015879 | 0.497127801 | 0.893496231 |
| 0.107974311 | 0.678972405 | 0.497155347 | 0.893496231 |
| 0.113082699 | -0.678889003 | 0.497208194 | 0.893496231 |
| 0.075733972 | 0.678783384 | 0.497275123 | 0.893496231 |
| 0.236956292 | 0.678760137 | 0.497289856 | 0.893496231 |
| 3.232916251 | -0.67875912 | 0.4972905 | 0.893496231 |
| 0.160686286 | 0.678732784 | 0.49730719 | 0.893496231 |
| 0.518697135 | 0.678697146 | 0.497329775 | 0.893496231 |
| 1.493375828 | 0.678686586 | 0.497336467 | 0.893496231 |
| 0.21853989 | 0.67866582 | 0.497349628 | 0.893496231 |
| 1.623186422 | -0.678605887 | 0.497387612 | 0.893496231 |
| 0.529184644 | 0.678589567 | 0.497397955 | 0.893496231 |
| 0.268294538 | -0.67844614 | 0.497488862 | 0.893496231 |

| | | | |
|---|---|---|---|
| 1.061965753 | -0.678419141 | 0.497505976 | 0.893496231 |
| 0.821297981 | -0.678384682 | 0.497527819 | 0.893496231 |
| 1.99260838 | 0.678363773 | 0.497541073 | 0.893496231 |
| 0.290484258 | 0.678363541 | 0.49754122 | 0.893496231 |
| 0.545479932 | -0.67824351 | 0.497617309 | 0.893496231 |
| 0.20315604 | -0.678224218 | 0.49762954 | 0.893496231 |
| 0.229392148 | 0.678195182 | 0.497647947 | 0.893496231 |
| 2.064455606 | -0.678137527 | 0.497684499 | 0.893496231 |
| 0.489930025 | -0.678086971 | 0.497716551 | 0.893496231 |
| 0.49851975 | -0.678040238 | 0.497746181 | 0.893496231 |
| 0.171532652 | 0.678000023 | 0.497771679 | 0.893496231 |
| 0.204173077 | -0.677957957 | 0.497798351 | 0.893496231 |
| 1.143973344 | 0.677940733 | 0.497809272 | 0.893496231 |
| 1.555737938 | -0.677937807 | 0.497811127 | 0.893496231 |
| 0.60036087 | -0.677920779 | 0.497821924 | 0.893496231 |
| 0.378254719 | -0.677904961 | 0.497831954 | 0.893496231 |
| 0.378254719 | -0.677904961 | 0.497831954 | 0.893496231 |
| 0.378254719 | -0.677904961 | 0.497831954 | 0.893496231 |
| 0.378254719 | -0.677904961 | 0.497831954 | 0.893496231 |
| 0.61343816 | -0.677890917 | 0.497840859 | 0.893496231 |
| 1.27142616 | -0.67788898 | 0.497842088 | 0.893496231 |
| 0.206143594 | -0.677816169 | 0.497888258 | 0.893529501 |
| 0.365445258 | 0.677764646 | 0.497920931 | 0.893529501 |
| 0.16936128 | 0.677755775 | 0.497926556 | 0.893529501 |
| 0.401177536 | -0.677633483 | 0.498004111 | 0.89358937 |
| 0.247078529 | -0.677558614 | 0.498051594 | 0.89358937 |
| 0.199066277 | -0.677543048 | 0.498061467 | 0.89358937 |
| 0.440789933 | 0.677499288 | 0.498089222 | 0.89358937 |
| 2.622363366 | 0.677459475 | 0.498114474 | 0.89358937 |
| 0.585601787 | 0.67743519 | 0.498129878 | 0.89358937 |
| 0.201128453 | 0.677423095 | 0.498137549 | 0.89358937 |
| 2.026108686 | -0.677322225 | 0.498201533 | 0.89358937 |
| 3.242057829 | 0.677303773 | 0.498213238 | 0.89358937 |
| 0.265995844 | 0.677276014 | 0.498230847 | 0.89358937 |
| 0.563950058 | -0.67726715 | 0.498236469 | 0.89358937 |
| 3.234344388 | -0.677230849 | 0.498259498 | 0.89358937 |
| 0.322320357 | 0.677228234 | 0.498261157 | 0.89358937 |
| 2.642859111 | -0.677218056 | 0.498267613 | 0.89358937 |
| 1.402444275 | 0.677178223 | 0.498292883 | 0.893595274 |
| 0.150758276 | 0.677142998 | 0.49831523 | 0.893595935 |
| 1.213760962 | 0.677057303 | 0.498369598 | 0.893647977 |
| 1.136588513 | 0.676983808 | 0.498416228 | 0.893647977 |
| 0.351829717 | -0.676912613 | 0.498461401 | 0.893647977 |
| 0.209771214 | 0.676907035 | 0.49846494 | 0.893647977 |
| 0.45742196 | 0.676879011 | 0.498482722 | 0.893647977 |

| | | | |
| --- | --- | --- | --- |
| 0.573595283 | 0.676854976 | 0.498497973 | 0.893647977 |
| 1.019554806 | -0.676814633 | 0.498523573 | 0.893647977 |
| 0.172439732 | 0.676814246 | 0.498523818 | 0.893647977 |
| 2.065076109 | -0.676785486 | 0.498542068 | 0.893647977 |
| 0.242196421 | -0.676596262 | 0.498662151 | 0.893823822 |
| 2.619365444 | -0.676549321 | 0.498691943 | 0.893834014 |
| 2.056645755 | -0.676432544 | 0.49876606 | 0.893834014 |
| 0.634272396 | 0.676428384 | 0.498768701 | 0.893834014 |
| 0.85001819 | 0.676364042 | 0.498809541 | 0.893834014 |
| 0.408720469 | 0.676339151 | 0.498825341 | 0.893834014 |
| 0.275132996 | -0.676319036 | 0.498838109 | 0.893834014 |
| 0.240005363 | 0.676314886 | 0.498840744 | 0.893834014 |
| 3.237004648 | 0.676237079 | 0.498890135 | 0.893834014 |
| 0.100920169 | -0.676224356 | 0.498898211 | 0.893834014 |
| 0.292426053 | 0.676184563 | 0.498923473 | 0.893834014 |
| 0.230368715 | -0.676147352 | 0.498947095 | 0.893834014 |
| 0.087502588 | -0.67614137 | 0.498950893 | 0.893834014 |
| 0.244273654 | 0.676131989 | 0.498956848 | 0.893834014 |
| 0.145387655 | 0.676102426 | 0.498975616 | 0.893834014 |
| 0.503901755 | -0.676019573 | 0.499028218 | 0.893888857 |
| 0.19862329 | 0.67593995 | 0.499078772 | 0.893894023 |
| 2.095604017 | 0.675934881 | 0.49908199 | 0.893894023 |
| 0.071227157 | -0.675887527 | 0.499112058 | 0.893894023 |
| 3.238210905 | -0.675830992 | 0.499147955 | 0.893894023 |
| 3.243198622 | -0.67581437 | 0.49915851 | 0.893894023 |
| 0.328737304 | -0.675760159 | 0.499192934 | 0.893894023 |
| 0.179454373 | 0.675674825 | 0.499247123 | 0.893894023 |
| 2.046035072 | -0.675656547 | 0.499258731 | 0.893894023 |
| 3.232497855 | 0.675575231 | 0.499310372 | 0.893894023 |
| 0.353325402 | -0.675554649 | 0.499323443 | 0.893894023 |
| 0.095659784 | 0.675499007 | 0.499358782 | 0.893894023 |
| 1.319275164 | -0.675459308 | 0.499383996 | 0.893894023 |
| 0.689967733 | -0.675430695 | 0.499402169 | 0.893894023 |
| 2.666671372 | -0.675412477 | 0.499413741 | 0.893894023 |
| 0.256540892 | -0.675384843 | 0.499431292 | 0.893894023 |
| 0.227848305 | 0.675352216 | 0.499452017 | 0.893894023 |
| 0.368459539 | 0.675347983 | 0.499454705 | 0.893894023 |
| 0.218835589 | -0.675336138 | 0.499462229 | 0.893894023 |
| 0.275766832 | -0.675334563 | 0.499463229 | 0.893894023 |
| 0.22385873 | -0.675281309 | 0.499497057 | 0.893894023 |
| 1.144484717 | 0.675260559 | 0.499510238 | 0.893894023 |
| 0.11910235 | -0.675249996 | 0.499516947 | 0.893894023 |
| 1.304325364 | -0.675189033 | 0.499555673 | 0.893894023 |
| 3.235375718 | -0.675184177 | 0.499558758 | 0.893894023 |
| 0.799845621 | -0.675058603 | 0.499638533 | 0.893973992 |

| | | | |
|---|---|---|---|
| 0.184062376 | -0.675044608 | 0.499647425 | 0.893973992 |
| 0.478583686 | 0.674910554 | 0.499732595 | 0.894087033 |
| 0.12694366 | -0.674859063 | 0.499765311 | 0.894106223 |
| 0.147776811 | 0.674722759 | 0.499851922 | 0.894183212 |
| 0.63140953 | -0.674722117 | 0.49985233 | 0.894183212 |
| 0.316349641 | 0.674623548 | 0.499914968 | 0.894255919 |
| 0.342535613 | 0.674563533 | 0.499953108 | 0.894283471 |
| 0.298055586 | 0.674530091 | 0.499974361 | 0.894283471 |
| 0.300619145 | -0.674459423 | 0.500019274 | 0.894321563 |
| 0.619063034 | 0.674416041 | 0.500046847 | 0.894321563 |
| 2.056590943 | -0.674392757 | 0.500061646 | 0.894321563 |
| 0.340480366 | 0.674191222 | 0.500189749 | 0.894511319 |
| 1.096436935 | -0.67412117 | 0.500234281 | 0.89455161 |
| 2.05171344 | -0.674086376 | 0.500256401 | 0.89455182 |
| 1.094062982 | 0.673980746 | 0.500323554 | 0.894566449 |
| 0.425060157 | -0.673972867 | 0.500328564 | 0.894566449 |
| 2.051859737 | 0.673969683 | 0.500330588 | 0.894566449 |
| 0.122864172 | 0.673798046 | 0.500439718 | 0.894641573 |
| 1.167004642 | -0.673791589 | 0.500443823 | 0.894641573 |
| 0.434856073 | -0.673782506 | 0.500449599 | 0.894641573 |
| 1.038181988 | -0.673765171 | 0.500460621 | 0.894641573 |
| 0.129548104 | 0.673682663 | 0.500513087 | 0.894663363 |
| 0.197692449 | 0.673676792 | 0.50051682 | 0.894663363 |
| 0.405743854 | 0.673552811 | 0.500595663 | 0.894736233 |
| 0.151961496 | 0.673501474 | 0.500628311 | 0.894736233 |
| 0.358582925 | -0.673475899 | 0.500644576 | 0.894736233 |
| 0.332371464 | -0.673461097 | 0.50065399 | 0.894736233 |
| 3.24949922 | -0.673425887 | 0.500676384 | 0.894736233 |
| 2.101937449 | -0.673405069 | 0.500689625 | 0.894736233 |
| 0.260519486 | 0.673051357 | 0.500914619 | 0.89508927 |
| 0.472681229 | -0.672926423 | 0.500994101 | 0.89508927 |
| 0.359774483 | -0.67291238 | 0.501003035 | 0.89508927 |
| 0.194090052 | 0.672878014 | 0.501024901 | 0.89508927 |
| 0.122878056 | -0.67287189 | 0.501028797 | 0.89508927 |
| 3.235187286 | -0.672830402 | 0.501055194 | 0.89508927 |
| 0.204309768 | 0.672815453 | 0.501064705 | 0.89508927 |
| 0.692945233 | -0.672793095 | 0.501078931 | 0.89508927 |
| 0.671992539 | -0.672783057 | 0.501085318 | 0.89508927 |
| 0.296338693 | 0.672610649 | 0.501195025 | 0.895245907 |
| 1.176455981 | -0.672556756 | 0.501229321 | 0.895266725 |
| 0.528433069 | 0.672523132 | 0.501250719 | 0.895266725 |
| 1.506251928 | 0.672295872 | 0.501395357 | 0.895485721 |
| 1.689844228 | -0.672200034 | 0.501456359 | 0.895524771 |
| 0.358404354 | 0.672175055 | 0.501472259 | 0.895524771 |
| 0.293320568 | -0.67214373 | 0.501492199 | 0.895524771 |

| | | | |
| --- | --- | --- | --- |
| 1.577236018 | 0.672097175 | 0.501521835 | 0.895524771 |
| 0.134580014 | -0.67208851 | 0.501527351 | 0.895524771 |
| 1.599107746 | -0.671937209 | 0.501623671 | 0.895657425 |
| 1.60146278 | -0.671785478 | 0.501720275 | 0.895724574 |
| 0.315229577 | -0.671772443 | 0.501728575 | 0.895724574 |
| 2.125608104 | -0.67167815 | 0.501788614 | 0.895724574 |
| 0.747231531 | -0.671671395 | 0.501792916 | 0.895724574 |
| 1.524130026 | 0.671631348 | 0.501818417 | 0.895724574 |
| 0.189353135 | 0.671589068 | 0.50184534 | 0.895724574 |
| 0.062407009 | -0.671545798 | 0.501872894 | 0.895724574 |
| 0.138397123 | 0.671454897 | 0.501930783 | 0.895724574 |
| 0.477616296 | -0.671442767 | 0.501938508 | 0.895724574 |
| 0.952710974 | -0.671414643 | 0.501956419 | 0.895724574 |
| 0.075682002 | 0.671331626 | 0.502009292 | 0.895724574 |
| 0.33644249 | -0.671319465 | 0.502017037 | 0.895724574 |
| 0.361530067 | -0.67131147 | 0.502022129 | 0.895724574 |
| 0.251903313 | 0.671307526 | 0.502024641 | 0.895724574 |
| 1.065959535 | 0.671208799 | 0.502087524 | 0.895724574 |
| 0.214893569 | -0.671194733 | 0.502096483 | 0.895724574 |
| 2.59460014 | 0.6711898 | 0.502099626 | 0.895724574 |
| 0.786513062 | -0.671187734 | 0.502100942 | 0.895724574 |
| 0.29918644 | 0.671121627 | 0.502143051 | 0.895724574 |
| 0.182020874 | 0.671113973 | 0.502147926 | 0.895724574 |
| 0.638736961 | -0.671092741 | 0.502161451 | 0.895724574 |
| 0.128869832 | 0.671053778 | 0.502186271 | 0.895724574 |
| 0.321924736 | 0.670959172 | 0.502246539 | 0.895724574 |
| 0.53059361 | -0.67095707 | 0.502247879 | 0.895724574 |
| 0.452641982 | 0.670906383 | 0.50228017 | 0.895724574 |
| 0.344998896 | 0.67084807 | 0.502317321 | 0.895724574 |
| 1.167981579 | -0.670797404 | 0.502349601 | 0.895724574 |
| 2.637591021 | -0.670792807 | 0.50235253 | 0.895724574 |
| 0.311882087 | -0.670789361 | 0.502354726 | 0.895724574 |
| 0.219558216 | -0.670771285 | 0.502366243 | 0.895724574 |
| 1.133432366 | -0.670725135 | 0.502395648 | 0.895724574 |
| 0.393611938 | -0.670654558 | 0.502440618 | 0.895724574 |
| 0.397458329 | -0.670606708 | 0.502471108 | 0.895724574 |
| 2.614935133 | -0.670604987 | 0.502472205 | 0.895724574 |
| 1.188960345 | -0.670592556 | 0.502480126 | 0.895724574 |
| 0.250516832 | 0.670551471 | 0.502506307 | 0.895724574 |
| 0.355204125 | 0.670538218 | 0.502514752 | 0.895724574 |
| 0.892599177 | 0.670504891 | 0.50253599 | 0.895724574 |
| 0.156839336 | -0.670478933 | 0.502552531 | 0.895724574 |
| 3.235443903 | 0.670458369 | 0.502565637 | 0.895724574 |
| 0.102146966 | 0.670392395 | 0.502607681 | 0.895724574 |
| 2.05007355 | -0.670388171 | 0.502610374 | 0.895724574 |

| | | | |
|---|---|---|---|
| 0.565757703 | -0.670362849 | 0.502626511 | 0.895724574 |
| 0.277627625 | 0.670356386 | 0.50263063 | 0.895724574 |
| 0.28834719 | 0.670195334 | 0.502733278 | 0.895830995 |
| 1.536265476 | -0.670145762 | 0.502764875 | 0.895830995 |
| 3.238656565 | -0.670093321 | 0.502798302 | 0.895830995 |
| 0.091009537 | -0.670039301 | 0.502832737 | 0.895830995 |
| 0.372724341 | -0.670034006 | 0.502836113 | 0.895830995 |
| 0.405826181 | -0.66991667 | 0.502910912 | 0.895830995 |
| 0.425283971 | -0.669907111 | 0.502917006 | 0.895830995 |
| 0.22938249 | -0.669771834 | 0.503003251 | 0.895830995 |
| 0.843897636 | 0.669754225 | 0.503014478 | 0.895830995 |
| 2.013466134 | 0.669731271 | 0.503029113 | 0.895830995 |
| 0.448714433 | 0.669720255 | 0.503036137 | 0.895830995 |
| 0.253815644 | 0.669702444 | 0.503047493 | 0.895830995 |
| 0.601758047 | 0.669651906 | 0.503079717 | 0.895830995 |
| 0.236619214 | 0.669618736 | 0.503100867 | 0.895830995 |
| 0.363252397 | 0.669568948 | 0.503132615 | 0.895830995 |
| 1.572394128 | 0.669561918 | 0.503137097 | 0.895830995 |
| 0.417357392 | 0.669558349 | 0.503139373 | 0.895830995 |
| 0.15578272 | -0.6695246 | 0.503160894 | 0.895830995 |
| 0.436823518 | 0.669518417 | 0.503164836 | 0.895830995 |
| 0.231521504 | -0.669511946 | 0.503168963 | 0.895830995 |
| 0.271202935 | -0.669503138 | 0.50317458 | 0.895830995 |
| 1.169212981 | -0.669467196 | 0.5031975 | 0.895830995 |
| 0.23521191 | 0.669460818 | 0.503201567 | 0.895830995 |
| 2.074717053 | 0.669364004 | 0.503263307 | 0.895830995 |
| 2.083390742 | 0.669344424 | 0.503275795 | 0.895830995 |
| 0.291912669 | -0.669342743 | 0.503276867 | 0.895830995 |
| 0.285109065 | -0.669318123 | 0.503292569 | 0.895830995 |
| 0.158207076 | -0.669295055 | 0.503307281 | 0.895830995 |
| 0.371784981 | -0.669192765 | 0.503372521 | 0.895892275 |
| 3.228472893 | 0.669171977 | 0.50338578 | 0.895892275 |
| 3.235041405 | -0.669059352 | 0.503457618 | 0.895980909 |
| 0.21005597 | -0.669013597 | 0.503486804 | 0.895993631 |
| 0.257316233 | 0.668943466 | 0.503531542 | 0.896029461 |
| 2.499992382 | -0.668912941 | 0.503551015 | 0.896029461 |
| 0.406097216 | -0.668818237 | 0.503611432 | 0.896071193 |
| 2.055052481 | -0.668807087 | 0.503618545 | 0.896071193 |
| 0.168285609 | 0.668683006 | 0.50369771 | 0.896109063 |
| 3.241465658 | 0.668660879 | 0.503711828 | 0.896109063 |
| 0.247896763 | 0.668630874 | 0.503730973 | 0.896109063 |
| 3.231906868 | 0.668612532 | 0.503742676 | 0.896109063 |
| 0.493498135 | -0.668601006 | 0.503750031 | 0.896109063 |
| 0.235967695 | -0.668522641 | 0.503800035 | 0.896120577 |
| 0.901398963 | -0.668514 | 0.503805548 | 0.896120577 |

| | | | |
|---|---|---|---|
| 0.138246045 | -0.66848724 | 0.503822624 | 0.896120577 |
| 1.016750877 | -0.668437124 | 0.503854605 | 0.896138256 |
| 3.237889235 | -0.668377916 | 0.503892388 | 0.896166254 |
| 1.659367733 | -0.668316474 | 0.5039316 | 0.896167357 |
| 0.173599426 | 0.66826549 | 0.503964138 | 0.896167357 |
| 1.079052651 | -0.668264228 | 0.503964943 | 0.896167357 |
| 0.397213694 | -0.668237361 | 0.50398209 | 0.896167357 |
| 0.344747395 | -0.66820426 | 0.504003217 | 0.896167357 |
| 0.449850946 | -0.668144146 | 0.504041584 | 0.896196385 |
| 0.865757969 | -0.668104129 | 0.504067126 | 0.896202607 |
| 0.255261782 | -0.667886266 | 0.504206195 | 0.896383171 |
| 2.598606025 | -0.667827887 | 0.504243463 | 0.896383171 |
| 0.273964902 | -0.667789593 | 0.504267911 | 0.896383171 |
| 0.231785803 | -0.667781172 | 0.504273287 | 0.896383171 |
| 0.294494087 | -0.667767908 | 0.504281755 | 0.896383171 |
| 0.534203596 | 0.667699415 | 0.504325483 | 0.896383171 |
| 1.148502047 | -0.667668914 | 0.504344957 | 0.896383171 |
| 0.530276922 | -0.667644328 | 0.504360655 | 0.896383171 |
| 0.453891875 | -0.667604342 | 0.504386185 | 0.896383171 |
| 0.538225611 | -0.667599694 | 0.504389153 | 0.896383171 |
| 1.639825854 | -0.667474488 | 0.5044691 | 0.896486065 |
| 0.101591851 | -0.667288904 | 0.504587612 | 0.89665748 |
| 0.697668398 | 0.667116806 | 0.504697526 | 0.896813602 |
| 0.238104084 | -0.66703723 | 0.504748353 | 0.896832281 |
| 3.232664677 | 0.667018714 | 0.50476018 | 0.896832281 |
| 0.179355583 | 0.666996745 | 0.504774212 | 0.896832281 |
| 0.619484507 | 0.666911572 | 0.504828619 | 0.896889752 |
| 0.178072174 | 0.666873634 | 0.504852854 | 0.896893618 |
| 2.63781915 | 0.666793721 | 0.504903904 | 0.896923941 |
| 0.854496341 | 0.666756322 | 0.504927797 | 0.896923941 |
| 0.131949478 | -0.666743319 | 0.504936103 | 0.896923941 |
| 1.552643737 | -0.666659773 | 0.50498948 | 0.896979566 |
| 0.367310778 | -0.666617963 | 0.505016192 | 0.896987827 |
| 0.267883692 | 0.666571419 | 0.50504593 | 0.89700146 |
| 0.331671912 | 0.666428483 | 0.505137262 | 0.897074855 |
| 0.306180705 | 0.666418709 | 0.505143507 | 0.897074855 |
| 0.530710415 | 0.666403156 | 0.505153446 | 0.897074855 |
| 2.618074305 | -0.666326052 | 0.505202717 | 0.897085684 |
| 2.586161924 | 0.66627243 | 0.505236984 | 0.897085684 |
| 3.238566858 | -0.666246209 | 0.505253742 | 0.897085684 |
| 0.397825028 | -0.666239123 | 0.50525827 | 0.897085684 |
| 0.191053632 | -0.666213369 | 0.505274729 | 0.897085684 |
| 0.075850554 | 0.666163817 | 0.505306398 | 0.897085684 |
| 0.443533581 | -0.666137214 | 0.5053234 | 0.897085684 |
| 0.335732514 | -0.666117409 | 0.505336058 | 0.897085684 |

| | | | |
| --- | --- | --- | --- |
| 2.04081281 | 0.665861675 | 0.505499519 | 0.897336686 |
| 0.199083713 | -0.665770846 | 0.505557582 | 0.897371897 |
| 0.408658829 | 0.665750411 | 0.505570646 | 0.897371897 |
| 0.698634043 | -0.665621544 | 0.505653032 | 0.897371897 |
| 2.518123516 | -0.66552881 | 0.505712323 | 0.897371897 |
| 0.125146538 | -0.665527472 | 0.505713178 | 0.897371897 |
| 0.339076292 | -0.665515527 | 0.505720816 | 0.897371897 |
| 2.669488096 | -0.665514878 | 0.505721231 | 0.897371897 |
| 1.992704097 | -0.66549318 | 0.505735104 | 0.897371897 |
| 0.67294686 | -0.665465448 | 0.505752836 | 0.897371897 |
| 0.113506094 | 0.665463024 | 0.505754386 | 0.897371897 |
| 0.467707012 | 0.6654509 | 0.505762139 | 0.897371897 |
| 0.395984643 | 0.66540274 | 0.505792933 | 0.897387374 |
| 0.722016414 | 0.665248482 | 0.505891576 | 0.897523222 |
| 0.247120964 | 0.665201857 | 0.505921393 | 0.897525807 |
| 0.586109352 | -0.665177167 | 0.505937183 | 0.897525807 |
| 0.17553866 | -0.66509754 | 0.505988108 | 0.897526675 |
| 0.796130874 | 0.665043178 | 0.506022876 | 0.897526675 |
| 0.827761574 | 0.665017978 | 0.506038994 | 0.897526675 |
| 0.255072815 | -0.664981715 | 0.506062188 | 0.897526675 |
| 0.466405563 | -0.664974309 | 0.506066925 | 0.897526675 |
| 0.559025002 | -0.664963116 | 0.506074084 | 0.897526675 |
| 3.229088047 | 0.664934798 | 0.506092197 | 0.897526675 |
| 0.720680499 | -0.664848174 | 0.506147607 | 0.897580442 |
| 3.237893666 | -0.664818376 | 0.506166668 | 0.897580442 |
| 3.234645361 | -0.664756123 | 0.506206491 | 0.897611911 |
| 0.792856936 | -0.664702266 | 0.506240944 | 0.897633856 |
| 0.147063713 | -0.664660226 | 0.506267839 | 0.897642397 |
| 1.038650381 | 0.664592843 | 0.506310948 | 0.897648818 |
| 0.244490626 | -0.664564632 | 0.506328997 | 0.897648818 |
| 0.197273524 | -0.664537883 | 0.506346111 | 0.897648818 |
| 0.275984564 | 0.66451653 | 0.506359773 | 0.897648818 |
| 1.093654072 | 0.664476636 | 0.506385298 | 0.897654929 |
| 0.213733951 | -0.664402359 | 0.506432823 | 0.897700036 |
| 0.297523732 | -0.664290765 | 0.506504231 | 0.897787471 |
| 2.002130928 | 0.664242448 | 0.506535149 | 0.897799479 |
| 0.104745393 | 0.664149707 | 0.506594499 | 0.897799479 |
| 0.220169015 | -0.664102004 | 0.506625028 | 0.897799479 |
| 0.565781879 | -0.664098956 | 0.506626978 | 0.897799479 |
| 1.634193752 | -0.663993426 | 0.506694519 | 0.897799479 |
| 2.05598202 | -0.663982357 | 0.506701603 | 0.897799479 |
| 2.621473847 | -0.663971996 | 0.506708235 | 0.897799479 |
| 2.581053362 | -0.663955559 | 0.506718755 | 0.897799479 |
| 0.426200626 | 0.663899077 | 0.506754907 | 0.897799479 |
| 0.18659419 | 0.663874331 | 0.506770747 | 0.897799479 |

| | | | |
|---|---|---|---|
| 2.059491333 | -0.663872322 | 0.506772033 | 0.897799479 |
| 0.548730591 | 0.663839002 | 0.50679336 | 0.897799479 |
| 0.527092939 | -0.66379526 | 0.50682136 | 0.897799479 |
| 0.319725795 | -0.663758968 | 0.506844591 | 0.897799479 |
| 0.223296788 | -0.663731347 | 0.506862273 | 0.897799479 |
| 2.80457311 | -0.66372816 | 0.506864313 | 0.897799479 |
| 0.509415091 | -0.663594819 | 0.506949674 | 0.897911559 |
| 0.618692882 | 0.663451819 | 0.507041228 | 0.897988664 |
| 0.141600938 | -0.663397274 | 0.507076151 | 0.897988664 |
| 0.121918305 | -0.663391956 | 0.507079556 | 0.897988664 |
| 0.197996565 | -0.66338884 | 0.507081552 | 0.897988664 |
| 0.357397554 | -0.66331052 | 0.507131701 | 0.898029693 |
| 0.240523992 | -0.663283192 | 0.507149199 | 0.898029693 |
| 0.838218002 | -0.663249174 | 0.507170983 | 0.898029693 |
| 1.145985687 | -0.663141557 | 0.507239897 | 0.898112605 |
| 0.510230015 | 0.663045514 | 0.507301405 | 0.898182394 |
| 0.332397364 | -0.662947462 | 0.507364203 | 0.898198895 |
| 0.445125465 | -0.662935023 | 0.50737217 | 0.898198895 |
| 1.042029789 | -0.662894389 | 0.507398195 | 0.898198895 |
| 0.792766411 | 0.662890312 | 0.507400807 | 0.898198895 |
| 0.36527684 | -0.662858501 | 0.507421182 | 0.898198895 |
| 0.393178801 | 0.662805493 | 0.507455135 | 0.898219891 |
| 0.273055711 | -0.662707004 | 0.507518223 | 0.89827517 |
| 0.210345518 | 0.662609437 | 0.507580725 | 0.89827517 |
| 2.02618016 | 0.66260035 | 0.507586546 | 0.89827517 |
| 0.715943998 | 0.662584537 | 0.507596676 | 0.89827517 |
| 0.097320163 | 0.662584293 | 0.507596833 | 0.89827517 |
| 1.04883227 | -0.662503014 | 0.507648904 | 0.89828644 |
| 0.234566123 | 0.662502206 | 0.507649422 | 0.89828644 |
| 0.208989241 | -0.662456326 | 0.507678816 | 0.89828644 |
| 1.130265695 | -0.66243641 | 0.507691576 | 0.89828644 |
| 0.182642397 | 0.66228738 | 0.507787063 | 0.898374443 |
| 0.502828106 | -0.66222496 | 0.50782706 | 0.898374443 |
| 1.711419772 | 0.662192686 | 0.507847741 | 0.898374443 |
| 1.537940715 | -0.662181419 | 0.507854961 | 0.898374443 |
| 2.069889509 | -0.662173425 | 0.507860083 | 0.898374443 |
| 0.369635997 | 0.662124483 | 0.507891446 | 0.898374443 |
| 1.57994297 | -0.662078791 | 0.507920727 | 0.898374443 |
| 0.686607596 | 0.662056238 | 0.507935181 | 0.898374443 |
| 0.575503058 | 0.66199454 | 0.507974721 | 0.898374443 |
| 0.386961759 | -0.6619755 | 0.507986923 | 0.898374443 |
| 0.21596075 | -0.661905287 | 0.508031923 | 0.898374443 |
| 3.234376249 | -0.661851592 | 0.508066338 | 0.898374443 |
| 1.569123853 | 0.661838703 | 0.508074599 | 0.898374443 |
| 0.173017796 | -0.661813738 | 0.508090601 | 0.898374443 |

| | | | |
|---|---|---|---|
| 0.386099901 | 0.66175593 | 0.508127654 | 0.898374443 |
| 1.117992323 | 0.661754838 | 0.508128354 | 0.898374443 |
| 0.195731291 | 0.661752192 | 0.50813005 | 0.898374443 |
| 1.564388669 | 0.661738167 | 0.508139039 | 0.898374443 |
| 0.126164552 | 0.661675875 | 0.508178969 | 0.898405971 |
| 0.541060403 | -0.661598758 | 0.508228404 | 0.8984543 |
| 0.203826904 | 0.661487012 | 0.508300041 | 0.898520871 |
| 1.640420114 | -0.661471072 | 0.50831026 | 0.898520871 |
| 1.108612782 | -0.661374817 | 0.508371972 | 0.898590889 |
| 0.149233758 | -0.661259917 | 0.508445642 | 0.898682037 |
| 0.416092079 | 0.661127879 | 0.508530307 | 0.898792612 |
| 0.141498327 | 0.660968251 | 0.508632675 | 0.89886156 |
| 1.272175646 | 0.660967742 | 0.508633001 | 0.89886156 |
| 1.608450621 | -0.660963625 | 0.508635642 | 0.89886156 |
| 1.156077379 | -0.660824515 | 0.508724859 | 0.898980151 |
| 2.060214321 | 0.660782471 | 0.508751826 | 0.898988732 |
| 0.421377501 | -0.660705077 | 0.508801467 | 0.899037377 |
| 1.593393038 | 0.660625047 | 0.508852802 | 0.899075655 |
| 0.538959454 | -0.660602358 | 0.508867356 | 0.899075655 |
| 1.101624558 | 0.660438276 | 0.508972616 | 0.899222554 |
| 1.589722027 | 0.66035586 | 0.509025491 | 0.899260519 |
| 2.637155718 | -0.660335832 | 0.509038341 | 0.899260519 |
| 1.088479423 | 0.660243142 | 0.509097811 | 0.899294238 |
| 0.097187676 | 0.660159532 | 0.509151459 | 0.899294238 |
| 3.239939379 | 0.660146631 | 0.509159737 | 0.899294238 |
| 0.623813826 | -0.660103815 | 0.509187211 | 0.899294238 |
| 1.554072568 | 0.66008038 | 0.509202249 | 0.899294238 |
| 0.406457191 | -0.660070164 | 0.509208804 | 0.899294238 |
| 1.073627931 | -0.660046679 | 0.509223875 | 0.899294238 |
| 0.422575858 | 0.660017327 | 0.50924271 | 0.899294238 |
| 0.393699006 | -0.659995847 | 0.509256494 | 0.899294238 |
| 0.085209641 | 0.659877444 | 0.50933248 | 0.899367856 |
| 0.108345097 | -0.659861951 | 0.509342423 | 0.899367856 |
| 0.416155812 | -0.65981445 | 0.509372909 | 0.899382626 |
| 0.218019118 | -0.659640055 | 0.509484843 | 0.899443612 |
| 0.190947123 | -0.659638699 | 0.509485714 | 0.899443612 |
| 0.364575436 | -0.659637918 | 0.509486215 | 0.899443612 |
| 0.2344593 | -0.659611188 | 0.509503373 | 0.899443612 |
| 0.345942674 | 0.659588308 | 0.50951806 | 0.899443612 |
| 3.232833382 | 0.65951543 | 0.509564841 | 0.89945078 |
| 2.15914958 | -0.659513056 | 0.509566365 | 0.89945078 |
| 0.113945344 | 0.659297791 | 0.50970456 | 0.899557594 |
| 3.233831772 | -0.659281023 | 0.509715326 | 0.899557594 |
| 2.577131026 | 0.659276204 | 0.50971842 | 0.899557594 |
| 0.289779827 | 0.659255723 | 0.50973157 | 0.899557594 |

| | | | |
|---|---|---|---|
| 0.184959651 | 0.659246481 | 0.509737503 | 0.899557594 |
| 0.622007995 | 0.659160119 | 0.509792953 | 0.899580834 |
| 0.393423233 | -0.659152564 | 0.509797805 | 0.899580834 |
| 1.78915735 | 0.659122592 | 0.509817049 | 0.899580834 |
| 1.140939221 | 0.659041816 | 0.509868917 | 0.89960413 |
| 0.565759021 | -0.659000335 | 0.509895553 | 0.89960413 |
| 0.442689982 | 0.658998659 | 0.50989663 | 0.89960413 |
| 2.583372679 | -0.65894681 | 0.509929925 | 0.899623835 |
| 1.666270218 | -0.65860574 | 0.510148976 | 0.899971235 |
| 1.588601855 | 0.658549794 | 0.510184912 | 0.899974373 |
| 0.1324863 | -0.65853405 | 0.510195025 | 0.899974373 |
| 1.528178805 | 0.658344792 | 0.510316602 | 0.900131011 |
| 2.022507374 | 0.658326893 | 0.510328101 | 0.900131011 |
| 0.588212284 | -0.658168681 | 0.510429747 | 0.900261354 |
| 0.604513177 | -0.65813214 | 0.510453225 | 0.900261354 |
| 0.18329447 | -0.658101795 | 0.510472722 | 0.900261354 |
| 0.391150083 | 0.658062711 | 0.510497836 | 0.900261354 |
| 3.237943843 | -0.658012027 | 0.510530403 | 0.900261354 |
| 0.165783731 | 0.658005102 | 0.510534852 | 0.900261354 |
| 0.417762185 | -0.657897666 | 0.51060389 | 0.900344044 |
| 0.280348323 | 0.657782061 | 0.510678183 | 0.90041416 |
| 0.307379603 | -0.657766869 | 0.510687947 | 0.90041416 |
| 2.639667496 | 0.657707259 | 0.510726257 | 0.900424731 |
| 2.181165901 | 0.65766359 | 0.510754323 | 0.900424731 |
| 0.686423435 | -0.657654165 | 0.510760381 | 0.900424731 |
| 0.24833383 | 0.657478289 | 0.510873427 | 0.90047648 |
| 0.394363351 | 0.657461824 | 0.51088401 | 0.90047648 |
| 3.240680815 | -0.65744214 | 0.510896663 | 0.90047648 |
| 0.082712272 | -0.657413055 | 0.51091536 | 0.90047648 |
| 2.646366094 | -0.657389724 | 0.510930357 | 0.90047648 |
| 0.992200166 | -0.657287189 | 0.510996272 | 0.90047648 |
| 0.184209925 | -0.657256471 | 0.51101602 | 0.90047648 |
| 3.241067151 | -0.657254322 | 0.511017402 | 0.90047648 |
| 2.127217186 | -0.657219855 | 0.511039561 | 0.90047648 |
| 0.102908264 | -0.6572128 | 0.511044096 | 0.90047648 |
| 0.244960621 | -0.65720115 | 0.511051586 | 0.90047648 |
| 0.451990825 | -0.657157413 | 0.511079706 | 0.90047648 |
| 1.236731469 | 0.657156644 | 0.5110802 | 0.90047648 |
| 0.14937669 | 0.657126157 | 0.511099801 | 0.90047648 |
| 0.409302744 | -0.656999975 | 0.511180933 | 0.900514589 |
| 0.322282749 | 0.656993744 | 0.511184939 | 0.900514589 |
| 0.140003388 | -0.65690043 | 0.511244941 | 0.900514589 |
| 0.45710922 | -0.656871953 | 0.511263254 | 0.900514589 |
| 3.234611529 | 0.656857411 | 0.511272605 | 0.900514589 |
| 0.632666194 | -0.656851187 | 0.511276607 | 0.900514589 |

| | | | |
|---|---|---|---|
| 3.236699575 | 0.656817084 | 0.511298538 | 0.900514589 |
| 0.136350995 | 0.656798961 | 0.511310193 | 0.900514589 |
| 1.585169173 | 0.656782515 | 0.511320768 | 0.900514589 |
| 0.263907005 | -0.656732403 | 0.511352995 | 0.900532338 |
| 0.960342865 | -0.656638034 | 0.511413687 | 0.900600211 |
| 2.675091676 | -0.65649966 | 0.511502686 | 0.900680842 |
| 0.551045677 | 0.656443811 | 0.511538609 | 0.900680842 |
| 1.552852446 | -0.656430375 | 0.511547252 | 0.900680842 |
| 0.753750744 | -0.656410642 | 0.511559945 | 0.900680842 |
| 3.235667632 | -0.656386659 | 0.511575372 | 0.900680842 |
| 1.689945636 | -0.656360204 | 0.511592389 | 0.900680842 |
| 1.605397646 | -0.656248162 | 0.511664465 | 0.900705361 |
| 0.210823024 | -0.656218448 | 0.511683581 | 0.900705361 |
| 1.60721081 | 0.656209072 | 0.511689613 | 0.900705361 |
| 0.242879916 | -0.656200808 | 0.511694929 | 0.900705361 |
| 0.404818627 | -0.656126158 | 0.511742955 | 0.900726889 |
| 2.681904394 | 0.656086479 | 0.511768483 | 0.900726889 |
| 3.242840762 | -0.656042625 | 0.511796699 | 0.900726889 |
| 0.648609808 | -0.656014524 | 0.511814779 | 0.900726889 |
| 0.477364611 | 0.655962816 | 0.51184805 | 0.900726889 |
| 2.581294685 | 0.655943452 | 0.511860509 | 0.900726889 |
| 0.509380437 | 0.655940769 | 0.511862236 | 0.900726889 |
| 2.006071046 | -0.655799389 | 0.51195321 | 0.900822293 |
| 0.419991456 | 0.655787651 | 0.511960763 | 0.900822293 |
| 0.35462554 | 0.655702822 | 0.512015353 | 0.900844841 |
| 0.193080844 | 0.655686329 | 0.512025967 | 0.900844841 |
| 1.592314098 | 0.655664449 | 0.512040048 | 0.900844841 |
| 0.407476807 | -0.655538323 | 0.512121221 | 0.900882847 |
| 2.014087057 | 0.655519458 | 0.512133363 | 0.900882847 |
| 0.147418825 | 0.655430218 | 0.512190801 | 0.900882847 |
| 0.221314549 | 0.655382044 | 0.512221809 | 0.900882847 |
| 0.344833218 | -0.655349701 | 0.512242628 | 0.900882847 |
| 0.360097062 | -0.655326059 | 0.512257847 | 0.900882847 |
| 0.511572175 | -0.655304261 | 0.512271878 | 0.900882847 |
| 3.237944258 | -0.65527125 | 0.512293128 | 0.900882847 |
| 0.139699679 | 0.655261209 | 0.512299592 | 0.900882847 |
| 0.337336669 | -0.655152557 | 0.512369536 | 0.900882847 |
| 0.338261056 | -0.655127367 | 0.512385754 | 0.900882847 |
| 0.175398 | -0.655091199 | 0.512409038 | 0.900882847 |
| 1.058190472 | 0.655080957 | 0.512415632 | 0.900882847 |
| 3.231777072 | 0.655073407 | 0.512420492 | 0.900882847 |
| 0.20627142 | 0.65506539 | 0.512425654 | 0.900882847 |
| 0.239165609 | -0.655050901 | 0.512434983 | 0.900882847 |
| 1.599380148 | 0.655033857 | 0.512445956 | 0.900882847 |
| 3.2328627 | -0.654970441 | 0.512486786 | 0.900882847 |

| | | | |
|---|---|---|---|
| 0.503933301 | 0.654962096 | 0.512492159 | 0.900882847 |
| 0.528630494 | 0.6549063 | 0.512528084 | 0.900882847 |
| 1.55703296 | 0.654903463 | 0.51252991 | 0.900882847 |
| 0.682188869 | 0.654873633 | 0.512549117 | 0.900882847 |
| 0.280096746 | 0.654733162 | 0.51263957 | 0.901002881 |
| 1.154763625 | -0.65467846 | 0.512674797 | 0.901025844 |
| 2.662645374 | -0.654609279 | 0.512719348 | 0.90102766 |
| 3.235008022 | -0.654608031 | 0.512720152 | 0.90102766 |
| 0.636794935 | -0.654469273 | 0.512809517 | 0.901145756 |
| 0.439038037 | -0.654347521 | 0.512887936 | 0.90118273 |
| 0.303776316 | -0.654342084 | 0.512891439 | 0.90118273 |
| 0.731607381 | 0.654333367 | 0.512897053 | 0.90118273 |
| 0.765009409 | 0.654284394 | 0.512928598 | 0.901194305 |
| 2.009337967 | 0.654231879 | 0.512962426 | 0.901194305 |
| 1.147861845 | -0.65421991 | 0.512970136 | 0.901194305 |
| 1.214074045 | 0.653820034 | 0.513227758 | 0.901546599 |
| 0.090210459 | 0.653775516 | 0.513256443 | 0.901546599 |
| 1.099959319 | -0.653706142 | 0.513301146 | 0.901546599 |
| 0.397359141 | -0.653702855 | 0.513303264 | 0.901546599 |
| 0.255578858 | -0.653658349 | 0.513331943 | 0.901546599 |
| 0.252565246 | -0.653634505 | 0.513347309 | 0.901546599 |
| 0.194596384 | -0.653616558 | 0.513358874 | 0.901546599 |
| 2.565800417 | -0.65359162 | 0.513374945 | 0.901546599 |
| 1.128358104 | 0.653583083 | 0.513380446 | 0.901546599 |
| 0.410935102 | -0.653564526 | 0.513392405 | 0.901546599 |
| 1.55728276 | -0.653416657 | 0.513487703 | 0.901675003 |
| 0.415814463 | 0.653353938 | 0.513528127 | 0.901687495 |
| 3.230489612 | -0.653336803 | 0.513539171 | 0.901687495 |
| 2.635004859 | 0.653267738 | 0.513583687 | 0.901687778 |
| 2.635004859 | 0.653267738 | 0.513583687 | 0.901687778 |
| 0.222838559 | 0.653175717 | 0.513643003 | 0.901714619 |
| 1.58826034 | 0.653161112 | 0.513652418 | 0.901714619 |
| 1.60177287 | 0.65312882 | 0.513673234 | 0.901714619 |
| 0.175684074 | 0.653066906 | 0.513713146 | 0.901714619 |
| 0.264735803 | -0.653044902 | 0.513727331 | 0.901714619 |
| 3.232277891 | -0.653015645 | 0.513746193 | 0.901714619 |
| 0.078622626 | 0.653000682 | 0.513755839 | 0.901714619 |
| 0.457962324 | -0.652968789 | 0.5137764 | 0.901714619 |
| 1.151164854 | 0.652856617 | 0.513848719 | 0.901734182 |
| 1.105670783 | 0.652825102 | 0.513869039 | 0.901734182 |
| 2.031351158 | 0.652775578 | 0.51390097 | 0.901734182 |
| 1.567535938 | -0.652773157 | 0.513902532 | 0.901734182 |
| 1.091106921 | 0.652690245 | 0.513955993 | 0.901734182 |
| 0.169315301 | -0.65262914 | 0.513995395 | 0.901734182 |
| 2.078361239 | 0.652627503 | 0.51399645 | 0.901734182 |

| | | | |
| --- | --- | --- | --- |
| 0.258007791 | -0.65262158 | 0.51400027 | 0.901734182 |
| 2.093074455 | -0.652603048 | 0.51401222 | 0.901734182 |
| 0.421237612 | -0.652601626 | 0.514013137 | 0.901734182 |
| 1.13132818 | -0.652542019 | 0.514051575 | 0.901734182 |
| 0.39776716 | 0.652538743 | 0.514053688 | 0.901734182 |
| 0.403257794 | 0.652437131 | 0.514119217 | 0.901751702 |
| 0.407668334 | 0.652419086 | 0.514130855 | 0.901751702 |
| 1.473159952 | -0.65240775 | 0.514138166 | 0.901751702 |
| 0.319398925 | -0.652327093 | 0.514190186 | 0.901751702 |
| 0.463289465 | 0.652308079 | 0.514202449 | 0.901751702 |
| 0.467300096 | -0.652291594 | 0.514213082 | 0.901751702 |
| 3.228000617 | 0.652282528 | 0.514218929 | 0.901751702 |
| 2.583378955 | 0.652234413 | 0.514249963 | 0.901758045 |
| 0.136478371 | 0.652196824 | 0.514274209 | 0.901758045 |
| 0.39599879 | -0.652173763 | 0.514289083 | 0.901758045 |
| 0.291133717 | -0.651933166 | 0.514444289 | 0.901959301 |
| 1.306683396 | 0.651849967 | 0.514497964 | 0.901959301 |
| 0.892240247 | -0.651843655 | 0.514502036 | 0.901959301 |
| 0.122406285 | -0.651817551 | 0.514518878 | 0.901959301 |
| 1.740099057 | -0.651779734 | 0.514543277 | 0.901959301 |
| 0.321744127 | -0.6516502 | 0.514626855 | 0.901959301 |
| 0.253959102 | 0.651626864 | 0.514641913 | 0.901959301 |
| 1.106821012 | 0.651620809 | 0.514645821 | 0.901959301 |
| 0.293841714 | -0.651603655 | 0.514656889 | 0.901959301 |
| 0.110167499 | -0.651573141 | 0.514676579 | 0.901959301 |
| 1.165683176 | -0.651508671 | 0.514718181 | 0.901959301 |
| 1.564378168 | -0.651491162 | 0.514729481 | 0.901959301 |
| 0.490563974 | -0.65144319 | 0.514760438 | 0.901959301 |
| 0.12969038 | 0.65142426 | 0.514772654 | 0.901959301 |
| 2.072870987 | -0.65141087 | 0.514781296 | 0.901959301 |
| 2.072870987 | -0.65141087 | 0.514781296 | 0.901959301 |
| 0.2614826 | -0.651348403 | 0.51482161 | 0.901959301 |
| 1.9946033 | -0.651270484 | 0.514871898 | 0.901959301 |
| 0.340805042 | -0.651260272 | 0.514878489 | 0.901959301 |
| 0.557062631 | 0.651243194 | 0.514889512 | 0.901959301 |
| 2.017855585 | -0.651226059 | 0.514900571 | 0.901959301 |
| 0.15194283 | -0.651153144 | 0.514947634 | 0.901959301 |
| 1.049479485 | 0.651117629 | 0.514970557 | 0.901959301 |
| 0.352242893 | 0.651096685 | 0.514984076 | 0.901959301 |
| 0.344115766 | -0.651077436 | 0.514996501 | 0.901959301 |
| 0.070162244 | 0.651034138 | 0.515024451 | 0.901959301 |
| 0.306150136 | 0.65100651 | 0.515042284 | 0.901959301 |
| 0.532943141 | 0.650985193 | 0.515056046 | 0.901959301 |
| 0.138062462 | -0.650967793 | 0.515067278 | 0.901959301 |
| 0.427138018 | 0.650964529 | 0.515069385 | 0.901959301 |

| | | | |
|---|---|---|---|
| 0.260705283 | -0.650819568 | 0.515162967 | 0.902055553 |
| 0.098917828 | 0.650810652 | 0.515168723 | 0.902055553 |
| 0.250835259 | 0.650731013 | 0.51522014 | 0.902106732 |
| 2.112413497 | -0.650664061 | 0.515263368 | 0.902143571 |
| 1.213944733 | 0.650626399 | 0.515287685 | 0.902147298 |
| 0.356298741 | 0.650455993 | 0.515397719 | 0.902301087 |
| 3.245409227 | -0.650407682 | 0.515428916 | 0.902308758 |
| 1.599927997 | -0.650365098 | 0.515456416 | 0.902308758 |
| 2.097593143 | 0.650346111 | 0.515468678 | 0.902308758 |
| 0.356992657 | -0.650189027 | 0.515570128 | 0.902404935 |
| 0.087793693 | -0.650168334 | 0.515583493 | 0.902404935 |
| 0.341704369 | -0.650136357 | 0.515604146 | 0.902404935 |
| 0.566226208 | 0.650123575 | 0.515612402 | 0.902404935 |
| 0.431498384 | 0.64989936 | 0.515757232 | 0.902619556 |
| 0.184174726 | -0.649799122 | 0.515821986 | 0.902678584 |
| 1.111522605 | 0.649760293 | 0.515847071 | 0.902678584 |
| 0.082716303 | -0.649701211 | 0.515885241 | 0.902678584 |
| 0.597322818 | -0.649687542 | 0.515894073 | 0.902678584 |
| 2.623795684 | -0.64967532 | 0.515901969 | 0.902678584 |
| 1.535748165 | 0.649630099 | 0.515931186 | 0.902690857 |
| 0.241879757 | 0.649584976 | 0.515960341 | 0.902691058 |
| 1.956226591 | -0.649541926 | 0.515988156 | 0.902691058 |
| 1.069184151 | -0.649490795 | 0.516021194 | 0.902691058 |
| 0.23054835 | 0.649435209 | 0.516057113 | 0.902691058 |
| 0.370003308 | 0.649428599 | 0.516061384 | 0.902691058 |
| 2.173508425 | -0.649422678 | 0.51606521 | 0.902691058 |
| 0.23629502 | -0.649368144 | 0.516100449 | 0.902691058 |
| 2.667446807 | 0.649355041 | 0.516108917 | 0.902691058 |
| 0.150529677 | -0.649296194 | 0.516146945 | 0.90269443 |
| 3.232151195 | 0.649283345 | 0.516155249 | 0.90269443 |
| 1.618408817 | -0.649240664 | 0.516182832 | 0.90270384 |
| 0.682473996 | 0.649023789 | 0.516323 | 0.90291013 |
| 0.224569138 | -0.648929753 | 0.516383782 | 0.902977584 |
| 0.263471711 | -0.648861407 | 0.516427962 | 0.902991666 |
| 0.085327979 | 0.648822215 | 0.516453297 | 0.902991666 |
| 1.544765472 | -0.648814223 | 0.516458463 | 0.902991666 |
| 1.883399967 | -0.648723292 | 0.516517246 | 0.903022075 |
| 0.1875167 | 0.648718606 | 0.516520276 | 0.903022075 |
| 1.528991085 | -0.648639315 | 0.516571537 | 0.903051609 |
| 0.284451747 | 0.648623765 | 0.516581591 | 0.903051609 |
| 0.175286128 | -0.648549912 | 0.51662934 | 0.903052279 |
| 0.42709563 | 0.648512573 | 0.516653481 | 0.903052279 |
| 0.406089928 | -0.648457097 | 0.516689351 | 0.903052279 |
| 1.124060909 | 0.648456059 | 0.516690022 | 0.903052279 |
| 0.631239978 | 0.648435652 | 0.516703217 | 0.903052279 |

| | | | |
|---|---|---|---|
| 1.522337554 | 0.648417059 | 0.51671524 | 0.903052279 |
| 0.265632751 | -0.648376995 | 0.516741146 | 0.903058736 |
| 0.344441954 | -0.648316524 | 0.516780249 | 0.903088256 |
| 0.332029966 | -0.648241976 | 0.516828456 | 0.903108524 |
| 1.094052453 | 0.648221228 | 0.516841874 | 0.903108524 |
| 0.455565644 | -0.648129795 | 0.516901005 | 0.903108524 |
| 0.151416185 | 0.648117227 | 0.516909133 | 0.903108524 |
| 0.235164394 | 0.648074717 | 0.516936626 | 0.903108524 |
| 0.484240576 | -0.648066466 | 0.516941962 | 0.903108524 |
| 0.241811234 | -0.648058161 | 0.516947333 | 0.903108524 |
| 0.2682407 | 0.647720339 | 0.517165847 | 0.90345113 |
| 0.382642062 | 0.647686271 | 0.517187886 | 0.90345113 |
| 1.604620974 | 0.647632882 | 0.517222424 | 0.903472647 |
| 0.413018538 | 0.647554527 | 0.517273117 | 0.903502983 |
| 0.747628178 | 0.647537341 | 0.517284235 | 0.903502983 |
| 0.337422452 | -0.647404943 | 0.517369898 | 0.903613785 |
| 0.63224286 | 0.647322449 | 0.517423276 | 0.903651525 |
| 0.293982626 | 0.64730285 | 0.517435957 | 0.903651525 |
| 0.822831559 | -0.647149749 | 0.51753503 | 0.903717775 |
| 0.458386617 | 0.647134937 | 0.517544616 | 0.903717775 |
| 0.404310212 | -0.647127539 | 0.517549404 | 0.903717775 |
| 2.0124453 | 0.647106835 | 0.517562802 | 0.903717775 |
| 0.269468085 | 0.646936578 | 0.517672991 | 0.903820025 |
| 0.440357705 | -0.64689081 | 0.517702614 | 0.903820025 |
| 0.227565293 | -0.646875593 | 0.517712464 | 0.903820025 |
| 0.35901891 | 0.646852431 | 0.517727455 | 0.903820025 |
| 0.215846734 | 0.646815326 | 0.517751472 | 0.903820025 |
| 0.658271269 | 0.646802664 | 0.517759668 | 0.903820025 |
| 0.343340119 | -0.646775935 | 0.517776969 | 0.903820025 |
| 0.946582107 | -0.646687183 | 0.51783442 | 0.903829374 |
| 0.244897954 | -0.646664946 | 0.517848815 | 0.903829374 |
| 0.219921579 | -0.646664636 | 0.517849015 | 0.903829374 |
| 0.27337576 | 0.646603308 | 0.517888717 | 0.903859866 |
| 1.173673137 | -0.646528577 | 0.517937096 | 0.903897593 |
| 0.193915567 | 0.64647612 | 0.517971058 | 0.903897593 |
| 0.439134216 | 0.64645679 | 0.517983572 | 0.903897593 |
| 0.309553722 | -0.646382167 | 0.518031887 | 0.903897593 |
| 1.644203638 | -0.646370084 | 0.51803971 | 0.903897593 |
| 2.68598321 | 0.646345358 | 0.518055719 | 0.903897593 |
| 0.156809377 | -0.646272257 | 0.518103052 | 0.903897593 |
| 0.129627049 | 0.646249324 | 0.518117901 | 0.903897593 |
| 0.385322828 | -0.646217035 | 0.518138809 | 0.903897593 |
| 0.454791946 | -0.646156461 | 0.518178033 | 0.903897593 |
| 0.171687395 | -0.646108095 | 0.518209353 | 0.903897593 |
| 0.374822538 | -0.646089809 | 0.518221195 | 0.903897593 |

| | | | |
|---|---|---|---|
| 0.353321543 | -0.646047212 | 0.518248781 | 0.903897593 |
| 1.539376075 | 0.646036166 | 0.518255934 | 0.903897593 |
| 0.32385643 | -0.646000943 | 0.518278745 | 0.903897593 |
| 0.869682167 | -0.645954693 | 0.518308697 | 0.903897593 |
| 0.659637405 | -0.645916756 | 0.518333268 | 0.903897593 |
| 3.23247819 | 0.645901928 | 0.518342871 | 0.903897593 |
| 0.757837574 | 0.645895833 | 0.518346818 | 0.903897593 |
| 2.076355048 | 0.645883251 | 0.518354968 | 0.903897593 |
| 0.422163106 | 0.645810401 | 0.518402152 | 0.903936939 |
| 0.732821753 | 0.645779762 | 0.518421997 | 0.903936939 |
| 0.720632585 | -0.645700655 | 0.518473236 | 0.903987514 |
| 3.234458318 | 0.645608506 | 0.518532927 | 0.904005748 |
| 0.459789334 | 0.645592571 | 0.51854325 | 0.904005748 |
| 0.41844951 | -0.645581537 | 0.518550397 | 0.904005748 |
| 0.368494139 | -0.645477886 | 0.518617544 | 0.904015573 |
| 0.138215785 | -0.645475029 | 0.518619396 | 0.904015573 |
| 0.565026266 | -0.645469871 | 0.518622737 | 0.904015573 |
| 0.141933793 | -0.645352132 | 0.518699016 | 0.904046659 |
| 0.439017094 | -0.64531313 | 0.518724285 | 0.904046659 |
| 0.249526082 | -0.645293209 | 0.518737193 | 0.904046659 |
| 0.206338527 | -0.645279895 | 0.518745819 | 0.904046659 |
| 0.812302702 | 0.645262842 | 0.518756868 | 0.904046659 |
| 1.609039954 | 0.645223233 | 0.518782533 | 0.904046659 |
| 0.081910325 | 0.645202111 | 0.518796218 | 0.904046659 |
| 1.149565648 | 0.645018977 | 0.518914888 | 0.904180794 |
| 0.607785576 | -0.644921535 | 0.518978035 | 0.904180794 |
| 0.832246704 | 0.644816073 | 0.519046385 | 0.904180794 |
| 1.069972209 | -0.644814745 | 0.519047245 | 0.904180794 |
| 0.203174366 | -0.644753281 | 0.519087082 | 0.904180794 |
| 2.697677342 | 0.644750615 | 0.51908881 | 0.904180794 |
| 0.268844963 | -0.644706092 | 0.519117668 | 0.904180794 |
| 0.279132555 | -0.644680791 | 0.519134067 | 0.904180794 |
| 2.682777416 | 0.644667913 | 0.519142414 | 0.904180794 |
| 0.318457707 | 0.644656039 | 0.519150111 | 0.904180794 |
| 0.293392778 | -0.644635933 | 0.519163143 | 0.904180794 |
| 0.313729804 | 0.644635236 | 0.519163595 | 0.904180794 |
| 0.078421756 | 0.644612436 | 0.519178374 | 0.904180794 |
| 0.16242765 | -0.644571665 | 0.519204802 | 0.904180794 |
| 3.228669794 | 0.644485494 | 0.519260661 | 0.904180794 |
| 0.665532539 | 0.644465695 | 0.519273496 | 0.904180794 |
| 0.472101148 | 0.644453782 | 0.519281219 | 0.904180794 |
| 1.091148044 | 0.644446667 | 0.519285831 | 0.904180794 |
| 1.59421545 | -0.64442376 | 0.519300682 | 0.904180794 |
| 2.693929039 | -0.644397097 | 0.519317967 | 0.904180794 |
| 0.126815233 | 0.644291047 | 0.51938672 | 0.904257055 |

| | | | |
|---|---|---|---|
| 0.113173595 | 0.644170524 | 0.519464862 | 0.904257055 |
| 2.086017727 | -0.644167073 | 0.5194671 | 0.904257055 |
| 0.273414192 | -0.644094243 | 0.519514323 | 0.904257055 |
| 0.510906443 | 0.644074759 | 0.519526957 | 0.904257055 |
| 2.089837475 | 0.644015195 | 0.519565581 | 0.904257055 |
| 0.740147379 | 0.644002241 | 0.519573981 | 0.904257055 |
| 1.050574657 | 0.643995562 | 0.519578312 | 0.904257055 |
| 0.708489069 | -0.643990037 | 0.519581895 | 0.904257055 |
| 0.346047204 | 0.643973641 | 0.519592527 | 0.904257055 |
| 1.576020484 | 0.643952226 | 0.519606414 | 0.904257055 |
| 0.510488508 | -0.643886286 | 0.519649175 | 0.904292765 |
| 0.993946524 | 0.643780306 | 0.519717906 | 0.904373663 |
| 2.716551755 | -0.64372607 | 0.519753082 | 0.90437889 |
| 0.200788464 | 0.643707081 | 0.519765397 | 0.90437889 |
| 2.654390597 | -0.643614181 | 0.519825652 | 0.904419981 |
| 0.445107417 | -0.643573579 | 0.519851988 | 0.904419981 |
| 2.03694682 | -0.643524556 | 0.519883787 | 0.904419981 |
| 0.100783984 | 0.64348697 | 0.519908167 | 0.904419981 |
| 0.355427771 | 0.643396894 | 0.519966599 | 0.904419981 |
| 0.409278413 | -0.643365745 | 0.519986805 | 0.904419981 |
| 0.20536464 | 0.643245977 | 0.520064504 | 0.904419981 |
| 1.144974893 | -0.643242426 | 0.520066808 | 0.904419981 |
| 0.251379381 | -0.643239825 | 0.520068496 | 0.904419981 |
| 0.19356305 | -0.643206692 | 0.520089992 | 0.904419981 |
| 2.127737425 | -0.643181131 | 0.520106576 | 0.904419981 |
| 0.60995005 | -0.643169483 | 0.520114132 | 0.904419981 |
| 3.234793854 | 0.6431641 | 0.520117626 | 0.904419981 |
| 0.28169533 | -0.643151688 | 0.520125678 | 0.904419981 |
| 2.021264484 | -0.643125362 | 0.520142759 | 0.904419981 |
| 0.775452244 | -0.643020287 | 0.520210936 | 0.904419981 |
| 0.255204666 | -0.643019171 | 0.52021166 | 0.904419981 |
| 0.255204666 | -0.643019171 | 0.52021166 | 0.904419981 |
| 0.255204666 | -0.643019171 | 0.52021166 | 0.904419981 |
| 1.06365992 | 0.642884748 | 0.520298887 | 0.904480537 |
| 0.178013523 | 0.64288009 | 0.52030191 | 0.904480537 |
| 1.091142788 | 0.642862646 | 0.520313229 | 0.904480537 |
| 0.554496221 | -0.642808584 | 0.520348312 | 0.904502851 |
| 0.337694804 | 0.642749526 | 0.520386639 | 0.904525115 |
| 0.282308047 | -0.642677239 | 0.520433553 | 0.904525115 |
| 0.852449989 | 0.642673648 | 0.520435884 | 0.904525115 |
| 0.111936327 | -0.64265173 | 0.520450109 | 0.904525115 |
| 0.585647362 | -0.642599696 | 0.52048388 | 0.904545142 |
| 0.098330681 | -0.642525134 | 0.520532275 | 0.904570098 |
| 0.790898327 | 0.642509017 | 0.520542736 | 0.904570098 |
| 0.675414494 | 0.642422352 | 0.520598991 | 0.904591707 |

| | | | |
| --- | --- | --- | --- |
| 1.214432273 | -0.642388305 | 0.520621091 | 0.904591707 |
| 1.708847414 | -0.642371579 | 0.520631949 | 0.904591707 |
| 0.154503799 | 0.642352308 | 0.520644458 | 0.904591707 |
| 1.641527063 | -0.642311268 | 0.5206711 | 0.904591707 |
| 0.308146276 | 0.642284211 | 0.520688664 | 0.904591707 |
| 0.280350284 | -0.642242776 | 0.520715563 | 0.904599784 |
| 2.06246352 | 0.642110917 | 0.520801168 | 0.904695149 |
| 2.07187914 | -0.642056743 | 0.520836341 | 0.904695149 |
| 1.615647994 | 0.642028213 | 0.520854865 | 0.904695149 |
| 0.439097677 | -0.64199983 | 0.520873293 | 0.904695149 |
| 2.039473595 | 0.64198506 | 0.520882884 | 0.904695149 |
| 0.078984121 | 0.641952591 | 0.520903966 | 0.904695149 |
| 0.464776553 | 0.641872172 | 0.520956184 | 0.904747193 |
| 0.374346816 | -0.641760608 | 0.52102863 | 0.904749344 |
| 2.074880301 | -0.641752721 | 0.521033752 | 0.904749344 |
| 0.370553394 | -0.641749911 | 0.521035577 | 0.904749344 |
| 0.83309234 | -0.641733193 | 0.521046433 | 0.904749344 |
| 0.197095159 | -0.641567072 | 0.521154319 | 0.904898031 |
| 0.493388624 | 0.641435368 | 0.52123986 | 0.904911918 |
| 0.27935662 | 0.641404209 | 0.521260099 | 0.904911918 |
| 0.159317337 | 0.641357279 | 0.521290582 | 0.904911918 |
| 0.465930026 | -0.641341077 | 0.521301107 | 0.904911918 |
| 0.2639251 | -0.641337284 | 0.52130357 | 0.904911918 |
| 2.656435514 | -0.64130597 | 0.521323911 | 0.904911918 |
| 2.588145456 | 0.641281113 | 0.521340058 | 0.904911918 |
| 0.254706717 | 0.64125119 | 0.521359496 | 0.904911918 |
| 0.251551755 | -0.641226471 | 0.521375554 | 0.904911918 |
| 0.828519418 | -0.641212109 | 0.521384883 | 0.904911918 |
| 1.103055556 | -0.641094467 | 0.521461309 | 0.905005929 |
| 0.23697753 | -0.641048382 | 0.521491249 | 0.905008344 |
| 0.221673519 | 0.641023802 | 0.521507219 | 0.905008344 |
| 2.059513498 | 0.640900399 | 0.521587397 | 0.905108851 |
| 0.609750476 | -0.640834283 | 0.521630357 | 0.905144767 |
| 0.248390807 | -0.640767547 | 0.521673721 | 0.905150926 |
| 0.321175289 | -0.640705764 | 0.521713869 | 0.905150926 |
| 0.997944421 | 0.6406976 | 0.521719174 | 0.905150926 |
| 1.057002386 | 0.64069178 | 0.521722956 | 0.905150926 |
| 0.442054295 | -0.640576262 | 0.521798026 | 0.905242539 |
| 0.197327422 | -0.640408595 | 0.521906997 | 0.905252934 |
| 2.640743116 | 0.640399027 | 0.521913215 | 0.905252934 |
| 0.604387556 | 0.640396996 | 0.521914535 | 0.905252934 |
| 0.436063323 | 0.640366237 | 0.521934528 | 0.905252934 |
| 1.067371574 | -0.640317497 | 0.521966208 | 0.905252934 |
| 0.860564351 | -0.640299908 | 0.52197764 | 0.905252934 |
| 0.079419265 | 0.640298089 | 0.521978823 | 0.905252934 |

| | | | |
|---|---|---|---|
| 1.15326125 | -0.640259945 | 0.522003617 | 0.905252934 |
| 0.40976651 | -0.640258735 | 0.522004403 | 0.905252934 |
| 0.54074223 | -0.64013484 | 0.52208494 | 0.905286413 |
| 0.56627623 | 0.64013384 | 0.52208559 | 0.905286413 |
| 3.239650445 | -0.640122178 | 0.522093172 | 0.905286413 |
| 0.419332033 | 0.640092027 | 0.522112772 | 0.905286413 |
| 2.690896331 | -0.640014895 | 0.522162916 | 0.905334748 |
| 1.133945388 | 0.639954308 | 0.522202306 | 0.905342225 |
| 0.101986835 | -0.639939761 | 0.522211763 | 0.905342225 |
| 0.533848293 | 0.639855986 | 0.52226623 | 0.905373514 |
| 0.382016375 | 0.639843504 | 0.522274347 | 0.905373514 |
| 3.234299181 | 0.639791568 | 0.522308115 | 0.905393449 |
| 0.798819187 | 0.639685123 | 0.522377329 | 0.905458775 |
| 2.007539058 | -0.639665113 | 0.522390341 | 0.905458775 |
| 1.508586301 | -0.639576148 | 0.522448193 | 0.905472873 |
| 1.264408266 | 0.639570433 | 0.52245191 | 0.905472873 |
| 0.755092345 | 0.639549864 | 0.522465286 | 0.905472873 |
| 0.591273485 | -0.639323533 | 0.522612482 | 0.90568937 |
| 0.255322556 | 0.639280355 | 0.522640566 | 0.905691855 |
| 1.627463809 | -0.639237866 | 0.522668202 | 0.905691855 |
| 2.618280296 | -0.639218585 | 0.522680744 | 0.905691855 |
| 1.14648519 | -0.639125915 | 0.522741022 | 0.905734255 |
| 0.175529816 | -0.639112472 | 0.522749767 | 0.905734255 |
| 2.622612788 | -0.639055238 | 0.522786998 | 0.905760164 |
| 3.227351416 | 0.639017472 | 0.522811566 | 0.905764131 |
| 1.094016687 | 0.638964339 | 0.522846131 | 0.905785419 |
| 2.058142787 | -0.63884419 | 0.522924297 | 0.905818277 |
| 0.179285615 | -0.638800364 | 0.522952812 | 0.905818277 |
| 0.148146926 | 0.638791209 | 0.522958768 | 0.905818277 |
| 0.135086966 | -0.638736952 | 0.52299407 | 0.905818277 |
| 0.444281518 | 0.638708509 | 0.523012576 | 0.905818277 |
| 0.665836318 | -0.638677313 | 0.523032874 | 0.905818277 |
| 0.497723631 | -0.63864109 | 0.523056444 | 0.905818277 |
| 0.632289555 | 0.638570003 | 0.5231027 | 0.905818277 |
| 3.232441141 | -0.638556491 | 0.523111493 | 0.905818277 |
| 2.160606544 | 0.638555046 | 0.523112433 | 0.905818277 |
| 1.23958544 | -0.63854372 | 0.523119803 | 0.905818277 |
| 1.0010208 | -0.638524293 | 0.523132445 | 0.905818277 |
| 2.603476887 | 0.638404445 | 0.523210438 | 0.905872398 |
| 0.47317681 | -0.638388905 | 0.523220551 | 0.905872398 |
| 0.284605328 | 0.63833712 | 0.523254254 | 0.905872398 |
| 3.230870644 | -0.638320871 | 0.523264829 | 0.905872398 |
| 0.170815306 | -0.638276248 | 0.523293871 | 0.905872398 |
| 0.559422969 | -0.638270851 | 0.523297383 | 0.905872398 |
| 0.607419272 | -0.638229568 | 0.523324252 | 0.905880341 |

| | | | |
|---|---|---|---|
| 0.04830841 | 0.638084088 | 0.523418944 | 0.906005681 |
| 0.437874126 | 0.637936378 | 0.523515096 | 0.906074574 |
| 1.202047039 | -0.637929396 | 0.523519641 | 0.906074574 |
| 1.207102897 | -0.637920241 | 0.523525601 | 0.906074574 |
| 0.51167573 | -0.637828403 | 0.523585388 | 0.906127498 |
| 0.419713988 | -0.637670727 | 0.523688045 | 0.906127498 |
| 0.44941814 | -0.637647755 | 0.523703002 | 0.906127498 |
| 2.019937443 | 0.637574648 | 0.523750603 | 0.906127498 |
| 1.225286537 | -0.637563538 | 0.523757837 | 0.906127498 |
| 1.081141806 | 0.637562792 | 0.523758323 | 0.906127498 |
| 0.862392568 | -0.637517846 | 0.523787589 | 0.906127498 |
| 1.021650982 | 0.637460757 | 0.523824764 | 0.906127498 |
| 1.579647452 | 0.637458984 | 0.523825918 | 0.906127498 |
| 0.576182144 | -0.637451614 | 0.523830718 | 0.906127498 |
| 0.235820245 | -0.637449687 | 0.523831973 | 0.906127498 |
| 0.158399942 | 0.63739542 | 0.523867311 | 0.906127498 |
| 0.282502127 | 0.637387642 | 0.523872376 | 0.906127498 |
| 0.6141316 | 0.637359867 | 0.523890464 | 0.906127498 |
| 0.323687385 | 0.637359843 | 0.523890479 | 0.906127498 |
| 0.245126827 | 0.637212733 | 0.523986285 | 0.906254653 |
| 0.473953201 | 0.637086908 | 0.524068236 | 0.906357834 |
| 1.159937054 | 0.63697535 | 0.5241409 | 0.906439147 |
| 1.546527626 | 0.636946273 | 0.52415984 | 0.906439147 |
| 1.633689409 | 0.636881574 | 0.524201986 | 0.906473475 |
| 0.484190769 | -0.636810688 | 0.524248163 | 0.906486741 |
| 1.222877057 | 0.636714485 | 0.524310837 | 0.906486741 |
| 2.655988845 | 0.636654748 | 0.524349756 | 0.906486741 |
| 0.329684982 | 0.636645266 | 0.524355933 | 0.906486741 |
| 2.641433571 | -0.636612012 | 0.524377599 | 0.906486741 |
| 0.275851908 | -0.636602434 | 0.52438384 | 0.906486741 |
| 1.619843537 | 0.636596531 | 0.524387685 | 0.906486741 |
| 3.235614852 | 0.636570008 | 0.524404966 | 0.906486741 |
| 0.417214767 | -0.636561135 | 0.524410747 | 0.906486741 |
| 1.137660104 | 0.636520647 | 0.524437128 | 0.906486741 |
| 0.338509247 | -0.636426621 | 0.524498394 | 0.906486741 |
| 1.121827 | -0.636408735 | 0.524510049 | 0.906486741 |
| 0.103921303 | -0.636348006 | 0.524549622 | 0.906486741 |
| 1.090444206 | -0.636286863 | 0.524589466 | 0.906486741 |
| 0.172049623 | -0.636238209 | 0.524621173 | 0.906486741 |
| 0.112409314 | 0.636207451 | 0.524641217 | 0.906486741 |
| 0.214588547 | -0.636204665 | 0.524643033 | 0.906486741 |
| 3.22947559 | 0.636155601 | 0.524675009 | 0.906486741 |
| 0.066168906 | 0.63614414 | 0.524682478 | 0.906486741 |
| 0.223636626 | -0.636126985 | 0.524693659 | 0.906486741 |
| 0.200576269 | -0.63611948 | 0.52469855 | 0.906486741 |

| | | | |
|---|---|---|---|
| 0.603197036 | 0.636088455 | 0.52471877 | 0.906486741 |
| 0.249289364 | -0.63607866 | 0.524725154 | 0.906486741 |
| 0.188675391 | -0.636042979 | 0.524748409 | 0.906486741 |
| 3.24069136 | 0.63601439 | 0.524767043 | 0.906486741 |
| 1.276507656 | -0.635962272 | 0.524801013 | 0.906506908 |
| 1.091479633 | 0.635854235 | 0.524871434 | 0.906574719 |
| 0.078708354 | -0.635821084 | 0.524893043 | 0.906574719 |
| 0.366480394 | -0.635799423 | 0.524907164 | 0.906574719 |
| 0.08648801 | 0.635715304 | 0.524961999 | 0.906630914 |
| 1.133689738 | 0.635673958 | 0.524988954 | 0.906638953 |
| 2.07372454 | -0.635590951 | 0.525043069 | 0.906660805 |
| 1.042289327 | 0.635586139 | 0.525046206 | 0.906660805 |
| 0.433145709 | 0.635497407 | 0.525104058 | 0.906668182 |
| 0.12643136 | -0.635477554 | 0.525117002 | 0.906668182 |
| 0.132597374 | -0.635475862 | 0.525118105 | 0.906668182 |
| 0.229499004 | -0.635442775 | 0.525139678 | 0.906668182 |
| 1.600623071 | -0.635375698 | 0.525183414 | 0.906699267 |
| 0.090128842 | 0.635285299 | 0.52524236 | 0.906699267 |
| 0.64319139 | -0.635256664 | 0.525261032 | 0.906699267 |
| 1.069480746 | 0.635246366 | 0.525267748 | 0.906699267 |
| 0.727238407 | -0.635237917 | 0.525273257 | 0.906699267 |
| 0.385972425 | -0.635209963 | 0.525291486 | 0.906699267 |
| 0.166781477 | 0.635116476 | 0.525352452 | 0.906719533 |
| 0.139100392 | -0.635100058 | 0.525363159 | 0.906719533 |
| 2.655814291 | -0.634984096 | 0.525438788 | 0.906719533 |
| 0.061081695 | 0.634981799 | 0.525440286 | 0.906719533 |
| 0.690229827 | 0.634951487 | 0.525460056 | 0.906719533 |
| 0.946668966 | 0.634902384 | 0.525492082 | 0.906719533 |
| 0.224537082 | 0.63488172 | 0.52550556 | 0.906719533 |
| 0.672399104 | -0.63485408 | 0.525523589 | 0.906719533 |
| 0.359453239 | -0.634798216 | 0.525560027 | 0.906719533 |
| 0.477759365 | 0.634779156 | 0.52557246 | 0.906719533 |
| 0.269095306 | -0.634776037 | 0.525574494 | 0.906719533 |
| 0.134407893 | -0.634741433 | 0.525597066 | 0.906719533 |
| 2.624858642 | -0.634730161 | 0.525604419 | 0.906719533 |
| 2.621090236 | -0.634695569 | 0.525626984 | 0.906719533 |
| 0.239735219 | -0.634679074 | 0.525637744 | 0.906719533 |
| 2.12324387 | 0.634589991 | 0.525695858 | 0.906781307 |
| 3.237808859 | 0.634534626 | 0.525731977 | 0.906805138 |
| 2.569209801 | 0.634449954 | 0.525787218 | 0.906861948 |
| 0.557667241 | -0.634360439 | 0.525845621 | 0.906924208 |
| 0.141804215 | 0.634315438 | 0.525874983 | 0.906936377 |
| 0.423189591 | -0.634193531 | 0.525954529 | 0.907035088 |
| 1.0253425 | 0.634123077 | 0.526000503 | 0.907071498 |
| 0.447531804 | -0.6340928 | 0.526020261 | 0.907071498 |

| | | | |
|---|---|---|---|
| 0.541506112 | -0.634005897 | 0.526076974 | 0.90713082 |
| 0.24167358 | -0.633943778 | 0.526117514 | 0.907136333 |
| 0.215103209 | -0.633873255 | 0.526163541 | 0.907136333 |
| 1.305782928 | -0.633851322 | 0.526177856 | 0.907136333 |
| 1.87846452 | 0.633811385 | 0.526203922 | 0.907136333 |
| 0.312543677 | 0.633797786 | 0.526212798 | 0.907136333 |
| 0.094995054 | -0.633795885 | 0.526214039 | 0.907136333 |
| 0.267299291 | -0.633741241 | 0.526249706 | 0.907159355 |
| 1.535263825 | 0.633687852 | 0.526284555 | 0.907180965 |
| 0.251659068 | 0.633630277 | 0.526322137 | 0.907207285 |
| 0.436039755 | -0.633560996 | 0.526367362 | 0.907210321 |
| 2.628261615 | -0.633545017 | 0.526377793 | 0.907210321 |
| 0.201035627 | -0.633525034 | 0.526390838 | 0.907210321 |
| 0.720208678 | -0.633451594 | 0.526438782 | 0.907254493 |
| 0.884237359 | 0.63338106 | 0.52648483 | 0.907282274 |
| 0.210842168 | -0.633330621 | 0.526517761 | 0.907282274 |
| 0.239171735 | -0.633324363 | 0.526521847 | 0.907282274 |
| 0.098013713 | 0.633276039 | 0.526553398 | 0.907298188 |
| 0.316959965 | -0.633180721 | 0.526615634 | 0.907336822 |
| 0.631735577 | 0.633173343 | 0.526620452 | 0.907336822 |
| 0.141715596 | 0.633136991 | 0.526644188 | 0.907339269 |
| 0.288788292 | -0.633088946 | 0.526675561 | 0.90735487 |
| 0.423412297 | -0.633034549 | 0.526711081 | 0.907377617 |
| 0.482396065 | 0.632801302 | 0.526863407 | 0.907460919 |
| 2.555428549 | 0.632753846 | 0.526894401 | 0.907460919 |
| 0.198291146 | 0.632737025 | 0.526905387 | 0.907460919 |
| 0.276519696 | 0.63272379 | 0.526914031 | 0.907460919 |
| 3.238759532 | -0.632652432 | 0.52696064 | 0.907460919 |
| 1.340754478 | 0.632645654 | 0.526965067 | 0.907460919 |
| 1.542384998 | 0.632631689 | 0.526974188 | 0.907460919 |
| 0.102300512 | -0.632612111 | 0.526986977 | 0.907460919 |
| 0.769458879 | -0.632587547 | 0.527003021 | 0.907460919 |
| 1.435848928 | -0.632537851 | 0.527035483 | 0.907460919 |
| 0.486569877 | -0.632532668 | 0.527038869 | 0.907460919 |
| 0.080580227 | 0.632509055 | 0.527054293 | 0.907460919 |
| 0.382646442 | 0.632460855 | 0.52708578 | 0.907460919 |
| 0.117704553 | -0.632443635 | 0.527097029 | 0.907460919 |
| 0.147944528 | 0.632389916 | 0.527132122 | 0.907460919 |
| 1.070190436 | 0.632370345 | 0.527144907 | 0.907460919 |
| 0.392956675 | 0.632327421 | 0.527172949 | 0.907460919 |
| 1.625291562 | -0.632311667 | 0.527183241 | 0.907460919 |
| 0.442811529 | 0.632311265 | 0.527183504 | 0.907460919 |
| 1.266074136 | -0.632230017 | 0.527236585 | 0.907479587 |
| 0.096666362 | 0.632226339 | 0.527238989 | 0.907479587 |
| 1.128284202 | 0.632014719 | 0.52737726 | 0.907600077 |

| | | | |
|---|---|---|---|
| 0.349912814 | 0.631977433 | 0.527401624 | 0.907600077 |
| 0.193759925 | 0.631926338 | 0.527435012 | 0.907600077 |
| 0.251772297 | 0.631912718 | 0.527443913 | 0.907600077 |
| 1.115029766 | -0.631909138 | 0.527446252 | 0.907600077 |
| 0.727412273 | -0.631877818 | 0.527466719 | 0.907600077 |
| 0.193686608 | 0.631843042 | 0.527489445 | 0.907600077 |
| 0.649878008 | -0.631825801 | 0.527500713 | 0.907600077 |
| 2.109498534 | 0.631811746 | 0.527509898 | 0.907600077 |
| 0.252482724 | -0.631701702 | 0.527581815 | 0.907685403 |
| 0.603498706 | -0.631609088 | 0.527642347 | 0.907751133 |
| 0.190768955 | 0.631536693 | 0.527689665 | 0.907794127 |
| 0.501633305 | 0.631483959 | 0.527724135 | 0.907805235 |
| 0.529213947 | -0.631458498 | 0.527740777 | 0.907805235 |
| 0.667085581 | 0.631258186 | 0.527871722 | 0.907952452 |
| 0.325384439 | 0.63122851 | 0.527891123 | 0.907952452 |
| 2.001898679 | -0.631225097 | 0.527893354 | 0.907952452 |
| 2.668096909 | -0.631155955 | 0.527938558 | 0.907991788 |
| 0.45497834 | -0.631043711 | 0.528011944 | 0.908013397 |
| 0.268306956 | 0.63103724 | 0.528016176 | 0.908013397 |
| 1.117027659 | -0.631014365 | 0.528031132 | 0.908013397 |
| 0.109795381 | 0.630912893 | 0.528097481 | 0.908013397 |
| 1.667578583 | 0.630906931 | 0.52810138 | 0.908013397 |
| 2.583463987 | 0.630850975 | 0.52813797 | 0.908013397 |
| 0.130377289 | 0.630834547 | 0.528148712 | 0.908013397 |
| 2.048033972 | -0.630831518 | 0.528150693 | 0.908013397 |
| 0.178276291 | -0.63082481 | 0.528155079 | 0.908013397 |
| 0.16340324 | -0.630769547 | 0.528191218 | 0.908013397 |
| 0.367277942 | 0.630761035 | 0.528196784 | 0.908013397 |
| 1.003059409 | 0.630665312 | 0.528259385 | 0.908080463 |
| 3.235900525 | 0.630633077 | 0.528280466 | 0.908080463 |
| 0.498259273 | -0.630572786 | 0.528319898 | 0.908109851 |
| 0.298561427 | 0.630478591 | 0.528381505 | 0.908177351 |
| 0.769974179 | -0.63041751 | 0.528421458 | 0.908207627 |
| 1.215262307 | 0.630352518 | 0.528463969 | 0.908231403 |
| 0.311733232 | 0.63032806 | 0.528479968 | 0.908231403 |
| 1.514791446 | -0.630276411 | 0.528513753 | 0.908238514 |
| 1.083823145 | -0.630253436 | 0.528528783 | 0.908238514 |
| 0.267467955 | -0.63011129 | 0.528621774 | 0.908312766 |
| 2.651753555 | -0.630057987 | 0.528656646 | 0.908312766 |
| 1.162490954 | 0.630057456 | 0.528656994 | 0.908312766 |
| 0.328996738 | -0.630046465 | 0.528664184 | 0.908312766 |
| 0.259276882 | -0.629983855 | 0.528705147 | 0.908312766 |
| 0.371302092 | 0.629919947 | 0.528746961 | 0.908312766 |
| 0.120341219 | 0.629908136 | 0.528754689 | 0.908312766 |
| 0.083525522 | 0.629899537 | 0.528760316 | 0.908312766 |

| | | | |
| --- | --- | --- | --- |
| 2.609520625 | 0.629880068 | 0.528773055 | 0.908312766 |
| 0.452050385 | 0.629755983 | 0.528854248 | 0.908413859 |
| 0.263215291 | -0.629490597 | 0.529027923 | 0.908659769 |
| 0.981690929 | 0.629468922 | 0.529042109 | 0.908659769 |
| 0.630506595 | -0.629432243 | 0.529066115 | 0.908662615 |
| 0.510644973 | -0.629326633 | 0.529135239 | 0.908708639 |
| 0.232784126 | 0.629323007 | 0.529137612 | 0.908708639 |
| 2.019179825 | 0.629209097 | 0.529212174 | 0.908788906 |
| 1.169367207 | -0.629167596 | 0.529239341 | 0.908788906 |
| 2.086505944 | -0.629137007 | 0.529259365 | 0.908788906 |
| 0.579071857 | 0.629115018 | 0.529273759 | 0.908788906 |
| 0.499147471 | -0.629040817 | 0.529322334 | 0.908833931 |
| 0.14709909 | -0.628999509 | 0.529349378 | 0.908841983 |
| 2.590259632 | -0.628930048 | 0.529394853 | 0.908881679 |
| 0.678996053 | -0.628833411 | 0.529458124 | 0.908947378 |
| 0.432398239 | 0.628803311 | 0.529477832 | 0.908947378 |
| 0.368878426 | -0.628756024 | 0.529508794 | 0.908954329 |
| 0.190611973 | 0.628727496 | 0.529527474 | 0.908954329 |
| 2.165759944 | 0.628672792 | 0.529563294 | 0.908954329 |
| 0.164874677 | 0.628607965 | 0.529605745 | 0.908954329 |
| 1.097149243 | -0.628583924 | 0.529621488 | 0.908954329 |
| 1.107747927 | 0.628567448 | 0.529632277 | 0.908954329 |
| 1.184558812 | 0.628558137 | 0.529638374 | 0.908954329 |
| 2.021730376 | -0.628373693 | 0.529759166 | 0.909116514 |
| 1.087022553 | 0.628345551 | 0.529777597 | 0.909116514 |
| 1.685545881 | -0.62825146 | 0.529839225 | 0.909145748 |
| 1.560531943 | 0.62825126 | 0.529839355 | 0.909145748 |
| 1.009600603 | 0.628131409 | 0.529917859 | 0.909152929 |
| 2.06715495 | 0.628127344 | 0.529920521 | 0.909152929 |
| 0.10919595 | 0.628103718 | 0.529935998 | 0.909152929 |
| 1.55615193 | -0.628078385 | 0.529952592 | 0.909152929 |
| 2.581823303 | 0.628074183 | 0.529955345 | 0.909152929 |
| 0.265869628 | -0.6280079 | 0.529998765 | 0.909183863 |
| 0.327065174 | -0.627978384 | 0.5300181 | 0.909183863 |
| 2.65152469 | 0.627848445 | 0.530103227 | 0.909217738 |
| 2.005258779 | -0.627790461 | 0.530141216 | 0.909217738 |
| 0.729080824 | 0.627771289 | 0.530153777 | 0.909217738 |
| 0.505886316 | -0.627764739 | 0.530158068 | 0.909217738 |
| 0.086546552 | -0.62774777 | 0.530169186 | 0.909217738 |
| 0.483187893 | -0.627742012 | 0.530172959 | 0.909217738 |
| 0.389281894 | 0.627654739 | 0.530230141 | 0.909217738 |
| 0.344284039 | -0.627643657 | 0.530237403 | 0.909217738 |
| 2.593300077 | 0.62764105 | 0.530239111 | 0.909217738 |
| 0.67305797 | -0.627365192 | 0.530419879 | 0.909459928 |
| 1.104994042 | -0.627357242 | 0.530425089 | 0.909459928 |

| | | | |
| --- | --- | --- | --- |
| 1.639748651 | -0.62728398 | 0.530473103 | 0.909486317 |
| 0.24095036 | -0.627265493 | 0.530485219 | 0.909486317 |
| 0.092595776 | -0.627202071 | 0.530526786 | 0.909503096 |
| 1.094152637 | 0.6271823 | 0.530539744 | 0.909503096 |
| 1.211076755 | 0.627111923 | 0.530585872 | 0.909510197 |
| 0.5325577 | -0.627107722 | 0.530588626 | 0.909510197 |
| 1.67460544 | 0.627043356 | 0.530630816 | 0.90954417 |
| 0.734852777 | -0.627002005 | 0.530657921 | 0.909552285 |
| 2.666357229 | 0.626960253 | 0.53068529 | 0.909560851 |
| 0.116304789 | 0.626872221 | 0.530742998 | 0.909587532 |
| 0.576790982 | 0.626868251 | 0.5307456 | 0.909587532 |
| 0.364256391 | 0.626793083 | 0.530794878 | 0.909615987 |
| 0.464061218 | 0.626774672 | 0.530806948 | 0.909615987 |
| 0.207319427 | -0.62673355 | 0.530833908 | 0.909623847 |
| 0.496560121 | -0.626612657 | 0.53091317 | 0.909685882 |
| 3.230546085 | -0.626555756 | 0.530950478 | 0.909685882 |
| 0.176606972 | -0.626542652 | 0.53095907 | 0.909685882 |
| 0.524627581 | -0.626541834 | 0.530959606 | 0.909685882 |
| 1.158667923 | -0.626424522 | 0.531036529 | 0.909750516 |
| 0.178373978 | -0.626416054 | 0.531042083 | 0.909750516 |
| 0.11402933 | 0.626302278 | 0.531116692 | 0.909752877 |
| 2.110454438 | -0.626283424 | 0.531129057 | 0.909752877 |
| 0.235906883 | -0.626245546 | 0.531153897 | 0.909752877 |
| 0.306609482 | 0.626243357 | 0.531155333 | 0.909752877 |
| 0.574663387 | -0.626243346 | 0.53115534 | 0.909752877 |
| 0.12952684 | 0.626137008 | 0.53122508 | 0.909833999 |
| 0.13468863 | -0.626056449 | 0.531277916 | 0.909886164 |
| 1.680101537 | -0.626006388 | 0.531310751 | 0.90990407 |
| 0.942682906 | 0.625851079 | 0.531412625 | 0.910013001 |
| 0.113073105 | 0.625826805 | 0.531428548 | 0.910013001 |
| 0.138567164 | 0.625767162 | 0.531467674 | 0.910013001 |
| 0.35517194 | -0.625713886 | 0.531502623 | 0.910013001 |
| 3.244719879 | -0.625633833 | 0.531555142 | 0.910013001 |
| 1.035199949 | -0.625633676 | 0.531555245 | 0.910013001 |
| 0.368890195 | 0.62556227 | 0.531602093 | 0.910013001 |
| 0.144141338 | 0.625555396 | 0.531606603 | 0.910013001 |
| 0.56498046 | 0.62552737 | 0.531624991 | 0.910013001 |
| 0.203454029 | 0.625516765 | 0.531631949 | 0.910013001 |
| 0.102595402 | 0.625508401 | 0.531637436 | 0.910013001 |
| 2.08553824 | 0.625474988 | 0.531659359 | 0.910013001 |
| 3.238492497 | -0.625407906 | 0.531703375 | 0.910013001 |
| 0.21192676 | -0.62540343 | 0.531706312 | 0.910013001 |
| 0.451205925 | -0.625388293 | 0.531716244 | 0.910013001 |
| 1.009346654 | 0.625346096 | 0.531743932 | 0.910013001 |
| 1.565440543 | -0.625329451 | 0.531754855 | 0.910013001 |

| | | | |
|---|---|---|---|
| 0.218064385 | 0.625288784 | 0.53178154 | 0.910020365 |
| 0.521022091 | -0.625249706 | 0.531807183 | 0.910025945 |
| 0.164578419 | 0.625131011 | 0.531885076 | 0.910089924 |
| 0.503360719 | 0.625047663 | 0.531939776 | 0.910089924 |
| 0.168279807 | 0.625016009 | 0.531960551 | 0.910089924 |
| 0.539319775 | 0.625012272 | 0.531963004 | 0.910089924 |
| 0.12373494 | 0.62498207 | 0.531982826 | 0.910089924 |
| 0.223164901 | -0.624968143 | 0.531991967 | 0.910089924 |
| 0.875595602 | 0.624929364 | 0.532017419 | 0.910089924 |
| 0.57359979 | -0.62491988 | 0.532023644 | 0.910089924 |
| 0.20422838 | 0.62480486 | 0.53209914 | 0.910103815 |
| 0.26603638 | -0.624782532 | 0.532113797 | 0.910103815 |
| 3.240595967 | 0.624768131 | 0.53212325 | 0.910103815 |
| 0.215834852 | -0.624730803 | 0.532147753 | 0.910103815 |
| 0.150916584 | 0.624723788 | 0.532152358 | 0.910103815 |
| 0.706178816 | 0.624702899 | 0.53216607 | 0.910103815 |
| 0.498246243 | -0.624595565 | 0.532236531 | 0.910186031 |
| 0.471562484 | 0.624469118 | 0.532319545 | 0.910217121 |
| 0.237409995 | 0.624416326 | 0.532354206 | 0.910217121 |
| 0.727066902 | -0.624412993 | 0.532356394 | 0.910217121 |
| 1.198044421 | 0.624409915 | 0.532358415 | 0.910217121 |
| 0.419541489 | -0.624369321 | 0.532385068 | 0.910217121 |
| 0.230263884 | 0.624363281 | 0.532389034 | 0.910217121 |
| 0.657385426 | -0.624194954 | 0.532499561 | 0.910235058 |
| 0.505851318 | -0.624174565 | 0.532512949 | 0.910235058 |
| 0.189745783 | 0.62412622 | 0.532544696 | 0.910235058 |
| 0.152200734 | -0.624081145 | 0.532574296 | 0.910235058 |
| 0.275337596 | -0.62405297 | 0.532592798 | 0.910235058 |
| 1.129149785 | 0.624042446 | 0.53259971 | 0.910235058 |
| 2.025469121 | -0.624012329 | 0.532619489 | 0.910235058 |
| 0.563861963 | -0.624008813 | 0.532621797 | 0.910235058 |
| 0.449012492 | 0.623978765 | 0.532641531 | 0.910235058 |
| 1.060725597 | -0.62397602 | 0.532643334 | 0.910235058 |
| 1.126230812 | 0.623972281 | 0.532645789 | 0.910235058 |
| 0.548552899 | 0.623906072 | 0.532689273 | 0.910251642 |
| 0.311764217 | -0.623767164 | 0.532780507 | 0.910251642 |
| 2.170341313 | -0.623766626 | 0.53278086 | 0.910251642 |
| 0.718229428 | -0.62372265 | 0.532809745 | 0.910251642 |
| 2.066509724 | 0.62371877 | 0.532812294 | 0.910251642 |
| 0.11542271 | -0.623700351 | 0.532824393 | 0.910251642 |
| 0.512020353 | -0.623691411 | 0.532830265 | 0.910251642 |
| 0.635335532 | 0.62365657 | 0.532853151 | 0.910251642 |
| 0.910613952 | -0.623650731 | 0.532856986 | 0.910251642 |
| 3.231798591 | -0.623562369 | 0.532915031 | 0.910274099 |
| 0.571554885 | 0.623494229 | 0.532959794 | 0.910274099 |

| | | | |
| --- | --- | --- | --- |
| 1.570348912 | -0.623489063 | 0.532963187 | 0.910274099 |
| 0.28737209 | 0.623446254 | 0.532991311 | 0.910274099 |
| 0.722029393 | -0.623435388 | 0.532998449 | 0.910274099 |
| 0.514021451 | 0.623363032 | 0.533045986 | 0.910274099 |
| 0.524001849 | -0.623335613 | 0.533064 | 0.910274099 |
| 0.233208514 | 0.623204799 | 0.533149949 | 0.910274099 |
| 0.073726414 | -0.623194696 | 0.533156587 | 0.910274099 |
| 1.021643164 | 0.623079048 | 0.533232577 | 0.910274099 |
| 0.191575514 | 0.623076925 | 0.533233972 | 0.910274099 |
| 0.952994313 | -0.623068593 | 0.533239447 | 0.910274099 |
| 0.700326114 | 0.623000013 | 0.533284513 | 0.910274099 |
| 0.236154812 | -0.62299398 | 0.533288478 | 0.910274099 |
| 1.116189474 | 0.622937219 | 0.533325778 | 0.910274099 |
| 3.231624555 | 0.622934076 | 0.533327844 | 0.910274099 |
| 0.183895524 | -0.622892383 | 0.533355244 | 0.910274099 |
| 0.481762707 | -0.622855714 | 0.533379342 | 0.910274099 |
| 3.232719295 | -0.622792017 | 0.533421205 | 0.910274099 |
| 2.61929791 | 0.622785368 | 0.533425575 | 0.910274099 |
| 1.146867836 | -0.622774932 | 0.533432434 | 0.910274099 |
| 0.579433263 | 0.622767109 | 0.533437575 | 0.910274099 |
| 1.612143735 | -0.622754682 | 0.533445743 | 0.910274099 |
| 0.213950134 | -0.62274986 | 0.533448912 | 0.910274099 |
| 0.234158016 | -0.622740711 | 0.533454925 | 0.910274099 |
| 0.488428163 | 0.622733026 | 0.533459976 | 0.910274099 |
| 1.894639408 | -0.622681593 | 0.533493781 | 0.910274099 |
| 3.236351158 | 0.622676678 | 0.533497012 | 0.910274099 |
| 3.227755474 | 0.622463134 | 0.533637378 | 0.910402393 |
| 2.639060631 | -0.622462115 | 0.533638047 | 0.910402393 |
| 2.108017356 | -0.622456551 | 0.533641705 | 0.910402393 |
| 0.25417207 | 0.622426029 | 0.533661769 | 0.910402393 |
| 1.050930202 | -0.622346218 | 0.533714237 | 0.910440268 |
| 0.569028231 | -0.622320033 | 0.533731451 | 0.910440268 |
| 0.131826344 | 0.622249659 | 0.533777717 | 0.910440268 |
| 0.260708854 | 0.622235605 | 0.533786957 | 0.910440268 |
| 0.455464982 | 0.62222195 | 0.533795935 | 0.910440268 |
| 1.292250311 | -0.622127084 | 0.533858307 | 0.910505825 |
| 0.392081572 | -0.62209537 | 0.53387916 | 0.910505825 |
| 2.119503077 | -0.621960512 | 0.533967834 | 0.910618858 |
| 1.588245771 | 0.621923074 | 0.533992452 | 0.910622645 |
| 0.173910059 | 0.621859203 | 0.534034454 | 0.910634197 |
| 0.334541947 | 0.621844654 | 0.534044021 | 0.910634197 |
| 1.547587958 | 0.621758324 | 0.534100794 | 0.910692811 |
| 0.44166986 | 0.621682735 | 0.534150506 | 0.910739381 |
| 2.666813359 | 0.621588061 | 0.534212773 | 0.910775529 |
| 0.103745203 | -0.621582382 | 0.534216509 | 0.910775529 |

| | | | |
|---|---|---|---|
| 1.608288347 | -0.621500973 | 0.534270055 | 0.91079699 |
| 0.327982188 | -0.621495127 | 0.5342739 | 0.91079699 |
| 2.06761841 | -0.621357354 | 0.534364525 | 0.910878096 |
| 0.609410347 | 0.621354681 | 0.534366283 | 0.910878096 |
| 0.203478366 | -0.621255011 | 0.534431849 | 0.910908087 |
| 0.226302286 | -0.62122756 | 0.534449908 | 0.910908087 |
| 2.722003074 | 0.621225764 | 0.53445109 | 0.910908087 |
| 0.751493803 | -0.621185169 | 0.534477797 | 0.91091542 |
| 1.004433948 | -0.621028068 | 0.534581156 | 0.911019963 |
| 0.679572048 | -0.62101509 | 0.534589695 | 0.911019963 |
| 0.278195622 | -0.620959448 | 0.534626305 | 0.911019963 |
| 0.475712622 | -0.62095571 | 0.534628765 | 0.911019963 |
| 0.439686976 | 0.620883507 | 0.534676273 | 0.911062735 |
| 2.610230312 | 0.620772375 | 0.534749402 | 0.911084476 |
| 2.655345596 | -0.620712738 | 0.534788647 | 0.911084476 |
| 0.346434295 | -0.62069705 | 0.534798971 | 0.911084476 |
| 0.62172107 | -0.620692779 | 0.534801782 | 0.911084476 |
| 0.697027877 | 0.620669995 | 0.534816775 | 0.911084476 |
| 0.255746821 | 0.620623198 | 0.534847573 | 0.911084476 |
| 0.183006059 | -0.620586044 | 0.534872025 | 0.911084476 |
| 0.549365584 | 0.620559069 | 0.534889778 | 0.911084476 |
| 2.669540994 | -0.62053417 | 0.534906165 | 0.911084476 |
| 2.633680413 | -0.620523606 | 0.534913117 | 0.911084476 |
| 2.606237804 | -0.620479491 | 0.534942152 | 0.911095762 |
| 0.073146808 | -0.620377826 | 0.535009068 | 0.911171561 |
| 1.097098851 | -0.620273372 | 0.535077823 | 0.911216425 |
| 0.561917116 | 0.620201147 | 0.535125366 | 0.911216425 |
| 0.317586183 | -0.620133672 | 0.535169785 | 0.911216425 |
| 0.165408447 | 0.619991583 | 0.535263328 | 0.911216425 |
| 0.741508015 | -0.619976758 | 0.535273089 | 0.911216425 |
| 0.723253652 | 0.619948202 | 0.535291889 | 0.911216425 |
| 1.264926284 | 0.619947964 | 0.535292047 | 0.911216425 |
| 2.036481478 | 0.619918908 | 0.535311177 | 0.911216425 |
| 0.338926156 | -0.619906496 | 0.535319348 | 0.911216425 |
| 0.231037006 | 0.619868436 | 0.535344408 | 0.911216425 |
| 0.092854802 | 0.619852546 | 0.535354871 | 0.911216425 |
| 0.52079635 | 0.619851527 | 0.535355542 | 0.911216425 |
| 0.832885591 | 0.619847693 | 0.535358066 | 0.911216425 |
| 1.644304984 | 0.619830938 | 0.535369098 | 0.911216425 |
| 0.635248933 | 0.619827158 | 0.535371587 | 0.911216425 |
| 0.339981947 | -0.619669054 | 0.535475694 | 0.911254557 |
| 1.061567891 | 0.619636843 | 0.535496904 | 0.911254557 |
| 0.086040675 | 0.619616592 | 0.53551024 | 0.911254557 |
| 0.301971654 | 0.619601851 | 0.535519948 | 0.911254557 |
| 0.12460071 | -0.619557869 | 0.535548911 | 0.911254557 |

| | | | |
| --- | --- | --- | --- |
| 3.237169115 | -0.619551635 | 0.535553017 | 0.911254557 |
| 1.073444257 | 0.619535388 | 0.535563716 | 0.911254557 |
| 3.232341333 | 0.619493304 | 0.535591432 | 0.911254557 |
| 3.23524482 | 0.619486816 | 0.535595704 | 0.911254557 |
| 1.112063482 | 0.61939793 | 0.535654245 | 0.911316021 |
| 0.224133273 | -0.619286475 | 0.535727653 | 0.911368107 |
| 0.086583728 | -0.619261098 | 0.535744368 | 0.911368107 |
| 0.581541357 | 0.61924935 | 0.535752106 | 0.911368107 |
| 0.391122785 | -0.6191938 | 0.535788695 | 0.911392217 |
| 0.513734149 | -0.619158027 | 0.535812259 | 0.91139417 |
| 3.230151017 | 0.619028062 | 0.535897872 | 0.911463675 |
| 2.056962349 | 0.618996143 | 0.535918899 | 0.911463675 |
| 0.124889027 | -0.618986021 | 0.535925568 | 0.911463675 |
| 0.126285033 | -0.618940451 | 0.535955589 | 0.911463675 |
| 0.325656944 | 0.618925846 | 0.535965211 | 0.911463675 |
| 1.626013017 | 0.618697303 | 0.536115787 | 0.911681613 |
| 2.636150386 | 0.618632491 | 0.536158493 | 0.911716102 |
| 0.42409661 | 0.618597685 | 0.536181427 | 0.91171697 |
| 2.663306199 | -0.618548235 | 0.536214012 | 0.91171807 |
| 1.084996262 | -0.618528643 | 0.536226923 | 0.91171807 |
| 0.183730296 | 0.618445148 | 0.536281944 | 0.911761218 |
| 0.231602176 | -0.618375165 | 0.536328065 | 0.911761218 |
| 2.089179452 | -0.618349598 | 0.536344915 | 0.911761218 |
| 1.238583805 | -0.618328389 | 0.536358892 | 0.911761218 |
| 0.2831036 | -0.618319993 | 0.536364425 | 0.911761218 |
| 0.176424598 | 0.617898802 | 0.536642049 | 0.912182615 |
| 0.59572373 | 0.617843623 | 0.536678425 | 0.912182615 |
| 2.02119905 | 0.617841797 | 0.536679628 | 0.912182615 |
| 0.453454707 | 0.617787187 | 0.536715631 | 0.912205673 |
| 0.330592642 | -0.617679591 | 0.536786568 | 0.912278242 |
| 2.073344646 | 0.617654359 | 0.536803204 | 0.912278242 |
| 0.191832164 | -0.617605171 | 0.536835635 | 0.912292773 |
| 0.223922683 | -0.617550558 | 0.536871645 | 0.912292773 |
| 0.314571653 | 0.617539299 | 0.536879069 | 0.912292773 |
| 1.046901345 | 0.617435381 | 0.536947591 | 0.912344616 |
| 0.115298978 | 0.617414033 | 0.536961668 | 0.912344616 |
| 0.548745818 | 0.61739094 | 0.536976896 | 0.912344616 |
| 0.140558749 | 0.617329121 | 0.537017663 | 0.912371371 |
| 1.518378689 | -0.617261666 | 0.537062147 | 0.912371371 |
| 0.468870825 | -0.617246383 | 0.537072226 | 0.912371371 |
| 0.569408705 | 0.61723095 | 0.537082404 | 0.912371371 |
| 2.597751955 | 0.617134585 | 0.537145959 | 0.912441211 |
| 1.02297906 | -0.616957086 | 0.537263032 | 0.912512111 |
| 0.980729421 | 0.616929254 | 0.53728139 | 0.912512111 |
| 2.637163052 | -0.616898594 | 0.537301614 | 0.912512111 |

| | | | |
|---|---|---|---|
| 0.318803925 | -0.616897361 | 0.537302428 | 0.912512111 |
| 0.176778223 | -0.616882229 | 0.537312409 | 0.912512111 |
| 0.314188156 | 0.616867146 | 0.537322359 | 0.912512111 |
| 0.387190441 | -0.616738377 | 0.537407303 | 0.912594569 |
| 0.233250497 | 0.616667108 | 0.537454321 | 0.912594569 |
| 0.286558322 | -0.616634849 | 0.537475603 | 0.912594569 |
| 0.082046044 | 0.616614144 | 0.537489263 | 0.912594569 |
| 0.621285359 | -0.616613154 | 0.537489916 | 0.912594569 |
| 0.195850159 | 0.616574942 | 0.537515127 | 0.912594569 |
| 0.371849702 | -0.616555382 | 0.537528032 | 0.912594569 |
| 1.224619162 | 0.616343195 | 0.537668036 | 0.912688897 |
| 0.319139946 | -0.61631695 | 0.537685354 | 0.912688897 |
| 0.411287581 | -0.616296999 | 0.537698519 | 0.912688897 |
| 1.489926324 | 0.616292337 | 0.537701595 | 0.912688897 |
| 0.439343645 | 0.616156816 | 0.537791026 | 0.912688897 |
| 3.232741007 | -0.616085105 | 0.537838352 | 0.912688897 |
| 1.171203542 | -0.616070965 | 0.537847684 | 0.912688897 |
| 0.078088092 | -0.615889148 | 0.537967684 | 0.912688897 |
| 0.524485285 | 0.615868273 | 0.537981463 | 0.912688897 |
| 0.754308115 | 0.615860162 | 0.537986817 | 0.912688897 |
| 0.512959985 | -0.615857997 | 0.537988246 | 0.912688897 |
| 0.191894246 | -0.615832235 | 0.53800525 | 0.912688897 |
| 0.330027408 | -0.615767458 | 0.538048008 | 0.912688897 |
| 3.232665249 | 0.61559484 | 0.538161958 | 0.912688897 |
| 2.620005062 | -0.615594584 | 0.538162127 | 0.912688897 |
| 2.064010235 | 0.615586639 | 0.538167372 | 0.912688897 |
| 0.642035149 | 0.61548086 | 0.538237205 | 0.912688897 |
| 0.608617406 | -0.615443251 | 0.538262035 | 0.912688897 |
| 0.150675609 | 0.615428587 | 0.538271717 | 0.912688897 |
| 0.931042574 | 0.615419568 | 0.538277672 | 0.912688897 |
| 0.2529789 | -0.615362529 | 0.538315331 | 0.912688897 |
| 1.127794122 | -0.615340542 | 0.538329849 | 0.912688897 |
| 0.071084416 | 0.615278455 | 0.538370843 | 0.912688897 |
| 0.403020829 | 0.615275567 | 0.53837275 | 0.912688897 |
| 0.957676236 | 0.615256835 | 0.538385119 | 0.912688897 |
| 0.771068245 | 0.615250249 | 0.538389468 | 0.912688897 |
| 0.30629344 | 0.615226389 | 0.538405223 | 0.912688897 |
| 0.214408279 | 0.615195127 | 0.538425865 | 0.912688897 |
| 1.207663104 | 0.615170308 | 0.538442255 | 0.912688897 |
| 3.23539009 | 0.615141988 | 0.538460955 | 0.912688897 |
| 3.23539009 | 0.615141988 | 0.538460955 | 0.912688897 |
| 3.23539009 | 0.615141988 | 0.538460955 | 0.912688897 |
| 3.23539009 | 0.615141988 | 0.538460955 | 0.912688897 |
| 0.705794552 | 0.615136584 | 0.538464524 | 0.912688897 |
| 0.302271792 | -0.615083068 | 0.538499863 | 0.912688897 |

| | | | |
|---|---|---|---|
| 1.520085071 | -0.615075973 | 0.538504549 | 0.912688897 |
| 0.197734756 | -0.615063669 | 0.538512674 | 0.912688897 |
| 0.196999998 | -0.615029538 | 0.538535214 | 0.912688897 |
| 0.369678376 | 0.614879881 | 0.53863405 | 0.912688897 |
| 2.624105153 | -0.614835381 | 0.538663441 | 0.912688897 |
| 3.239813891 | -0.614833061 | 0.538664973 | 0.912688897 |
| 0.11442619 | 0.614795982 | 0.538689463 | 0.912688897 |
| 1.106750636 | -0.614759002 | 0.538713888 | 0.912688897 |
| 2.773583611 | -0.614745977 | 0.538722491 | 0.912688897 |
| 2.059981144 | 0.614729522 | 0.53873336 | 0.912688897 |
| 0.289142188 | 0.614725123 | 0.538736266 | 0.912688897 |
| 1.177312113 | 0.614665547 | 0.538775617 | 0.912688897 |
| 0.451626049 | -0.614615361 | 0.538808768 | 0.912688897 |
| 2.651532106 | -0.614593358 | 0.538823302 | 0.912688897 |
| 0.380749503 | 0.614572282 | 0.538837224 | 0.912688897 |
| 1.392181059 | 0.614563653 | 0.538842924 | 0.912688897 |
| 0.503262706 | 0.614476614 | 0.538900422 | 0.912688897 |
| 1.096563518 | -0.614446194 | 0.538920518 | 0.912688897 |
| 0.545457449 | 0.614432735 | 0.53892941 | 0.912688897 |
| 1.577295326 | -0.614411874 | 0.538943191 | 0.912688897 |
| 0.512599304 | -0.614388636 | 0.538958543 | 0.912688897 |
| 0.477702266 | -0.614374332 | 0.538967993 | 0.912688897 |
| 0.133336534 | -0.61435108 | 0.538983355 | 0.912688897 |
| 1.159367599 | 0.614322276 | 0.539002385 | 0.912688897 |
| 0.1624896 | 0.614293584 | 0.539021341 | 0.912688897 |
| 2.59724976 | 0.614263883 | 0.539040965 | 0.912688897 |
| 0.846517916 | 0.614213611 | 0.539074181 | 0.912688897 |
| 3.231908368 | -0.614180192 | 0.539096261 | 0.912688897 |
| 0.25050602 | 0.614176729 | 0.539098549 | 0.912688897 |
| 1.514452738 | 0.614116423 | 0.539138396 | 0.912688897 |
| 0.523491719 | -0.61411215 | 0.53914122 | 0.912688897 |
| 2.026265414 | 0.614094157 | 0.539153109 | 0.912688897 |
| 1.598713979 | -0.614065961 | 0.53917174 | 0.912688897 |
| 0.199897329 | -0.613998391 | 0.53921639 | 0.912688897 |
| 0.431155828 | -0.613987298 | 0.539223721 | 0.912688897 |
| 0.704386282 | -0.613976885 | 0.539230602 | 0.912688897 |
| 0.293766466 | -0.613954028 | 0.539245706 | 0.912688897 |
| 1.185285318 | 0.613940319 | 0.539254766 | 0.912688897 |
| 0.618161954 | 0.613774905 | 0.539364082 | 0.912688897 |
| 0.455922396 | -0.613773718 | 0.539364867 | 0.912688897 |
| 1.178903756 | 0.61371872 | 0.539401216 | 0.912688897 |
| 2.61775876 | -0.613658812 | 0.539440811 | 0.912688897 |
| 1.063034312 | -0.61364984 | 0.539446741 | 0.912688897 |
| 0.796788828 | -0.613611512 | 0.539472075 | 0.912688897 |
| 0.94480966 | -0.613539823 | 0.53951946 | 0.912688897 |

| | | | |
| --- | --- | --- | --- |
| 1.116112814 | -0.613483932 | 0.539556404 | 0.912688897 |
| 0.674402917 | 0.613427446 | 0.539593743 | 0.912688897 |
| 0.422596261 | 0.613418332 | 0.539599768 | 0.912688897 |
| 0.319296287 | -0.613382447 | 0.539623489 | 0.912688897 |
| 0.411749743 | 0.613351476 | 0.539643963 | 0.912688897 |
| 0.548478719 | -0.613293518 | 0.539682278 | 0.912688897 |
| 0.280148044 | 0.613291268 | 0.539683766 | 0.912688897 |
| 0.192343904 | -0.613287041 | 0.53968656 | 0.912688897 |
| 0.239688932 | -0.61323371 | 0.539721818 | 0.912688897 |
| 0.359423587 | -0.613217543 | 0.539732507 | 0.912688897 |
| 0.740390644 | -0.613212496 | 0.539735843 | 0.912688897 |
| 0.439891662 | -0.613201391 | 0.539743185 | 0.912688897 |
| 0.238112553 | -0.61319894 | 0.539744805 | 0.912688897 |
| 0.489794758 | 0.61319488 | 0.53974749 | 0.912688897 |
| 2.082221495 | 0.613188652 | 0.539751608 | 0.912688897 |
| 0.197922954 | -0.613107574 | 0.539805213 | 0.912688897 |
| 1.68170536 | 0.613093386 | 0.539814593 | 0.912688897 |
| 0.159236611 | 0.613093054 | 0.539814813 | 0.912688897 |
| 0.137350309 | 0.613072518 | 0.539828391 | 0.912688897 |
| 1.070557858 | -0.613070746 | 0.539829563 | 0.912688897 |
| 0.121156609 | -0.613038572 | 0.539850836 | 0.912688897 |
| 0.303704378 | -0.613000669 | 0.539875898 | 0.912693316 |
| 0.209481128 | 0.612840815 | 0.539981601 | 0.912766753 |
| 0.200172313 | -0.612808684 | 0.540002848 | 0.912766753 |
| 0.72690982 | 0.612804485 | 0.540005625 | 0.912766753 |
| 0.253089022 | 0.612799174 | 0.540009137 | 0.912766753 |
| 3.234971191 | -0.612708163 | 0.540069324 | 0.912830537 |
| 0.157194019 | 0.612658355 | 0.540102264 | 0.912848264 |
| 2.0514517 | 0.612550637 | 0.540173506 | 0.912930723 |
| 0.21376157 | -0.612324178 | 0.540323296 | 0.913119098 |
| 1.230251229 | 0.61229066 | 0.540345468 | 0.913119098 |
| 0.332393606 | -0.61228027 | 0.540352341 | 0.913119098 |
| 0.465361556 | 0.612238143 | 0.540380209 | 0.913128238 |
| 3.227333641 | 0.612167048 | 0.540427241 | 0.913137222 |
| 0.218440185 | 0.612162207 | 0.540430443 | 0.913137222 |
| 1.556507221 | -0.612108388 | 0.540466048 | 0.913159432 |
| 0.263316049 | -0.61206116 | 0.540497294 | 0.913174277 |
| 1.580139268 | -0.612000221 | 0.540537611 | 0.913176345 |
| 2.664669756 | -0.611954177 | 0.540568076 | 0.913176345 |
| 3.237364521 | -0.611947855 | 0.540572258 | 0.913176345 |
| 0.528795849 | 0.611917937 | 0.540592054 | 0.913176345 |
| 1.049064506 | -0.611889578 | 0.540610818 | 0.913176345 |
| 0.343616238 | 0.611750483 | 0.540702856 | 0.913293868 |
| 1.223646822 | 0.611578581 | 0.540816613 | 0.913448066 |
| 0.123362953 | 0.611375983 | 0.540950698 | 0.913603778 |

| | | | |
|---|---|---|---|
| 0.266399102 | -0.611342242 | 0.540973031 | 0.913603778 |
| 0.112651022 | 0.611337432 | 0.540976215 | 0.913603778 |
| 0.373717548 | 0.611247886 | 0.541035486 | 0.913606688 |
| 1.135421411 | -0.61123246 | 0.541045697 | 0.913606688 |
| 0.327344676 | -0.61118624 | 0.541076292 | 0.913606688 |
| 0.673202371 | -0.611137658 | 0.541108451 | 0.913606688 |
| 0.375504976 | 0.611121713 | 0.541119007 | 0.913606688 |
| 2.622847097 | -0.611084513 | 0.541143632 | 0.913606688 |
| 1.150728643 | 0.611057627 | 0.54116143 | 0.913606688 |
| 0.296122885 | 0.610964701 | 0.54122295 | 0.913606688 |
| 1.656921678 | -0.610957608 | 0.541227645 | 0.913606688 |
| 3.237551802 | 0.610949295 | 0.541233149 | 0.913606688 |
| 0.276702863 | 0.610880393 | 0.541278766 | 0.913606688 |
| 0.318967246 | -0.610859082 | 0.541292876 | 0.913606688 |
| 0.204187729 | 0.610857661 | 0.541293816 | 0.913606688 |
| 0.455115798 | 0.610800651 | 0.541331563 | 0.913606688 |
| 1.568228887 | -0.61071697 | 0.54138697 | 0.913606688 |
| 0.481935717 | -0.610693449 | 0.541402544 | 0.913606688 |
| 2.668404531 | 0.610631555 | 0.541443527 | 0.913606688 |
| 0.264264033 | 0.610631241 | 0.541443736 | 0.913606688 |
| 0.449860406 | -0.610537484 | 0.541505821 | 0.913606688 |
| 0.149394355 | -0.610508636 | 0.541524925 | 0.913606688 |
| 3.233970879 | 0.610485271 | 0.541540397 | 0.913606688 |
| 0.321820338 | 0.610465825 | 0.541553275 | 0.913606688 |
| 0.407909789 | 0.610461549 | 0.541556107 | 0.913606688 |
| 0.391874683 | -0.610436467 | 0.541572718 | 0.913606688 |
| 1.737268781 | 0.610355748 | 0.541626175 | 0.913606688 |
| 1.550140626 | 0.610338035 | 0.541637906 | 0.913606688 |
| 1.615647341 | -0.610335743 | 0.541639424 | 0.913606688 |
| 0.371280774 | -0.610301943 | 0.54166181 | 0.913606688 |
| 0.612886515 | 0.610290225 | 0.541669571 | 0.913606688 |
| 0.570238931 | -0.610288726 | 0.541670564 | 0.913606688 |
| 0.363928319 | -0.610282746 | 0.541674525 | 0.913606688 |
| 0.142703114 | -0.610089139 | 0.541802761 | 0.913739459 |
| 0.26448037 | -0.610019629 | 0.541848805 | 0.913739459 |
| 0.350803103 | 0.609976505 | 0.541877372 | 0.913739459 |
| 0.169190913 | -0.609874164 | 0.541945168 | 0.913739459 |
| 3.236407684 | 0.609852195 | 0.541959723 | 0.913739459 |
| 2.592622504 | 0.609838366 | 0.541968884 | 0.913739459 |
| 2.578076736 | 0.609831538 | 0.541973408 | 0.913739459 |
| 0.392194419 | 0.609815725 | 0.541983884 | 0.913739459 |
| 0.135590917 | -0.609774219 | 0.542011382 | 0.913739459 |
| 0.279145336 | -0.609753221 | 0.542025294 | 0.913739459 |
| 0.252029639 | 0.609742153 | 0.542032627 | 0.913739459 |
| 0.216877039 | 0.60971515 | 0.542050517 | 0.913739459 |

| | | | |
|---|---|---|---|
| 1.045258197 | 0.609664234 | 0.542084252 | 0.913739459 |
| 0.480499384 | 0.609628611 | 0.542107854 | 0.913739459 |
| 0.218871497 | 0.60962122 | 0.542112752 | 0.913739459 |
| 0.273853911 | 0.609573582 | 0.542144316 | 0.913739459 |
| 0.295445207 | -0.609522742 | 0.542178004 | 0.913739459 |
| 2.100528796 | 0.609516234 | 0.542182316 | 0.913739459 |
| 0.548969207 | -0.609463273 | 0.542217409 | 0.913739459 |
| 0.127276464 | 0.609459007 | 0.542220236 | 0.913739459 |
| 2.043450327 | 0.609433426 | 0.542237187 | 0.913739459 |
| 1.618304814 | 0.609400376 | 0.542259089 | 0.913739459 |
| 0.505853855 | 0.609372514 | 0.542277552 | 0.913739459 |
| 0.412892518 | -0.609305 | 0.542322294 | 0.913739459 |
| 0.116551718 | -0.609226981 | 0.542373999 | 0.913739459 |
| 2.665552635 | -0.609190731 | 0.542398023 | 0.913739459 |
| 0.976895837 | 0.609188009 | 0.542399827 | 0.913739459 |
| 2.089236572 | -0.609089084 | 0.542465393 | 0.913739459 |
| 3.242888355 | 0.609084363 | 0.542468522 | 0.913739459 |
| 0.296578817 | 0.609026541 | 0.542506847 | 0.913739459 |
| 1.229413453 | -0.609024231 | 0.542508378 | 0.913739459 |
| 0.505675252 | -0.608987296 | 0.54253286 | 0.913739459 |
| 0.11760764 | -0.608941551 | 0.542563182 | 0.913739459 |
| 3.237996492 | 0.608926951 | 0.542572859 | 0.913739459 |
| 0.205064295 | -0.608908532 | 0.542585068 | 0.913739459 |
| 0.347150494 | -0.608893938 | 0.542594743 | 0.913739459 |
| 0.500004453 | 0.608891312 | 0.542596483 | 0.913739459 |
| 1.499170957 | 0.608875072 | 0.542607248 | 0.913739459 |
| 3.237643224 | 0.608757918 | 0.54268491 | 0.913769702 |
| 0.692511969 | -0.608756151 | 0.542686082 | 0.913769702 |
| 0.194722162 | 0.60856374 | 0.542813645 | 0.913769702 |
| 0.207441502 | 0.608546306 | 0.542825204 | 0.913769702 |
| 1.588420715 | 0.608542573 | 0.542827679 | 0.913769702 |
| 0.527819402 | -0.608450479 | 0.54288874 | 0.913769702 |
| 0.71739724 | -0.608393177 | 0.542926736 | 0.913769702 |
| 0.174473808 | -0.608360108 | 0.542948663 | 0.913769702 |
| 0.674528276 | 0.608354428 | 0.542952429 | 0.913769702 |
| 1.020316367 | 0.60831002 | 0.542981876 | 0.913769702 |
| 0.47649725 | -0.608284737 | 0.542998642 | 0.913769702 |
| 0.72547257 | 0.608280786 | 0.543001262 | 0.913769702 |
| 0.533099736 | -0.608271009 | 0.543007746 | 0.913769702 |
| 2.090789222 | -0.608216679 | 0.543043774 | 0.913769702 |
| 1.568591902 | -0.608206736 | 0.543050367 | 0.913769702 |
| 0.207467691 | -0.608137918 | 0.543096006 | 0.913769702 |
| 0.542920159 | 0.608132593 | 0.543099537 | 0.913769702 |
| 0.258003339 | -0.608109862 | 0.543114612 | 0.913769702 |
| 0.572705141 | 0.608109473 | 0.54311487 | 0.913769702 |

| | | | |
|---|---|---|---|
| 0.704668012 | 0.608100369 | 0.543120907 | 0.913769702 |
| 0.322436173 | -0.608055202 | 0.543150862 | 0.913769702 |
| 0.495704007 | -0.608037715 | 0.54316246 | 0.913769702 |
| 1.500331131 | -0.607986945 | 0.543196132 | 0.913769702 |
| 0.2884308 | -0.607966698 | 0.543209561 | 0.913769702 |
| 1.668659596 | 0.607959327 | 0.54321445 | 0.913769702 |
| 1.348107799 | -0.60793696 | 0.543229285 | 0.913769702 |
| 0.483733695 | 0.607928873 | 0.543234649 | 0.913769702 |
| 0.319536024 | 0.607898952 | 0.543254495 | 0.913769702 |
| 3.246789057 | -0.607682702 | 0.543397938 | 0.913845264 |
| 3.246789057 | -0.607682702 | 0.543397938 | 0.913845264 |
| 0.82240795 | -0.60767206 | 0.543404997 | 0.913845264 |
| 0.305030586 | 0.607669364 | 0.543406786 | 0.913845264 |
| 0.682525356 | 0.607661806 | 0.543411799 | 0.913845264 |
| 3.2352001 | 0.60760534 | 0.543449258 | 0.913863015 |
| 1.554488397 | 0.607561004 | 0.543478671 | 0.913863015 |
| 0.607572264 | -0.607543092 | 0.543490554 | 0.913863015 |
| 0.559762459 | 0.607510371 | 0.543512262 | 0.913863015 |
| 0.59342129 | 0.607431136 | 0.54356483 | 0.913868304 |
| 0.509442794 | 0.607414182 | 0.543576079 | 0.913868304 |
| 0.35705233 | -0.607396055 | 0.543588106 | 0.913868304 |
| 0.326492171 | -0.607362751 | 0.543610203 | 0.913868304 |
| 0.29138196 | -0.607336239 | 0.543627793 | 0.913868304 |
| 0.156279822 | -0.607230992 | 0.543697628 | 0.913947912 |
| 0.194176785 | 0.607146626 | 0.543753609 | 0.914000448 |
| 0.281972487 | -0.607085178 | 0.543794386 | 0.914000448 |
| 0.673904977 | 0.60704788 | 0.543819138 | 0.914000448 |
| 0.142790375 | -0.606957392 | 0.543879189 | 0.914000448 |
| 1.675410044 | -0.606944831 | 0.543887525 | 0.914000448 |
| 0.349695254 | -0.606941169 | 0.543889955 | 0.914000448 |
| 0.630493498 | -0.606830517 | 0.543963393 | 0.914000448 |
| 0.432279083 | 0.606802127 | 0.543982236 | 0.914000448 |
| 0.313294539 | 0.60679675 | 0.543985805 | 0.914000448 |
| 0.195705243 | 0.606783355 | 0.543994696 | 0.914000448 |
| 0.305900759 | -0.606780788 | 0.5439964 | 0.914000448 |
| 0.458905717 | -0.606764319 | 0.544007331 | 0.914000448 |
| 2.007045735 | 0.606710555 | 0.544043016 | 0.914000448 |
| 0.236502676 | -0.606693157 | 0.544054564 | 0.914000448 |
| 0.560052038 | -0.606649682 | 0.544083422 | 0.914000448 |
| 0.77788266 | -0.60651016 | 0.544176038 | 0.914000448 |
| 2.104177968 | -0.606500914 | 0.544182176 | 0.914000448 |
| 0.117040543 | 0.606453515 | 0.544213641 | 0.914000448 |
| 3.235247828 | 0.606385185 | 0.544259004 | 0.914000448 |
| 0.093842169 | 0.60626033 | 0.544341896 | 0.914000448 |
| 0.222315928 | 0.606259671 | 0.544342334 | 0.914000448 |

| | | | |
|---|---|---|---|
| 2.626120382 | 0.606221699 | 0.544367545 | 0.914000448 |
| 0.503311067 | 0.606192092 | 0.544387204 | 0.914000448 |
| 0.349776327 | 0.606188906 | 0.544389319 | 0.914000448 |
| 0.192007985 | 0.606187225 | 0.544390435 | 0.914000448 |
| 0.434061185 | -0.606162647 | 0.544406754 | 0.914000448 |
| 0.153320177 | 0.6061165 | 0.544437395 | 0.914000448 |
| 0.248167148 | -0.606099324 | 0.5444488 | 0.914000448 |
| 1.07553742 | 0.606086221 | 0.5444575 | 0.914000448 |
| 0.585262705 | -0.606070838 | 0.544467715 | 0.914000448 |
| 0.649664591 | 0.606050362 | 0.544481311 | 0.914000448 |
| 1.577974266 | -0.60602194 | 0.544500184 | 0.914000448 |
| 0.464990912 | -0.605962038 | 0.544539962 | 0.914000448 |
| 2.048029457 | -0.605953826 | 0.544545415 | 0.914000448 |
| 0.221529934 | -0.605921178 | 0.544567096 | 0.914000448 |
| 0.391124414 | -0.605903935 | 0.544578546 | 0.914000448 |
| 0.253065527 | 0.605863082 | 0.544605677 | 0.914000448 |
| 2.670628877 | 0.605841745 | 0.544619846 | 0.914000448 |
| 1.617185889 | -0.605839583 | 0.544621282 | 0.914000448 |
| 3.24396636 | -0.605798495 | 0.544648569 | 0.914000448 |
| 2.621128353 | -0.605778107 | 0.54466211 | 0.914000448 |
| 1.009361723 | -0.605696807 | 0.544716105 | 0.914000448 |
| 0.381278865 | 0.605687794 | 0.544722091 | 0.914000448 |
| 1.636613128 | 0.605665298 | 0.544737032 | 0.914000448 |
| 0.122037329 | -0.605660091 | 0.54474049 | 0.914000448 |
| 1.595932295 | -0.605517761 | 0.544835027 | 0.914121344 |
| 2.062580113 | -0.605432815 | 0.544891452 | 0.914158213 |
| 0.680805592 | 0.605375792 | 0.544929332 | 0.914158213 |
| 2.02542256 | -0.605363418 | 0.544937552 | 0.914158213 |
| 0.252688902 | -0.605349289 | 0.544946938 | 0.914158213 |
| 0.504790265 | -0.605245284 | 0.545016031 | 0.91415898 |
| 0.134441381 | -0.605237646 | 0.545021106 | 0.91415898 |
| 1.117517799 | -0.60521877 | 0.545033646 | 0.91415898 |
| 3.229492671 | 0.605207634 | 0.545041044 | 0.91415898 |
| 2.668623844 | -0.605179379 | 0.545059816 | 0.91415898 |
| 0.094771758 | -0.604978134 | 0.545193526 | 0.914312911 |
| 0.170386425 | -0.60494637 | 0.545214632 | 0.914312911 |
| 2.044728506 | -0.604930018 | 0.545225497 | 0.914312911 |
| 0.480349101 | 0.604872384 | 0.545263794 | 0.914312911 |
| 0.170271597 | -0.604872021 | 0.545264035 | 0.914312911 |
| 0.220298063 | -0.604783691 | 0.545322731 | 0.91432821 |
| 0.311839392 | 0.604753771 | 0.545342615 | 0.91432821 |
| 0.711634043 | -0.604751636 | 0.545344033 | 0.91432821 |
| 2.636433936 | -0.604722926 | 0.545363112 | 0.91432821 |
| 2.096786132 | -0.604623445 | 0.545429225 | 0.914401346 |
| 0.109571108 | 0.604580954 | 0.545457465 | 0.914410984 |

| | | | |
|---|---|---|---|
| 0.421691869 | 0.604405669 | 0.545573968 | 0.914498996 |
| 0.2782064 | 0.604396263 | 0.54558022 | 0.914498996 |
| 0.337887484 | 0.604354049 | 0.545608279 | 0.914498996 |
| 0.250078011 | -0.604291283 | 0.545650001 | 0.914498996 |
| 3.228865361 | 0.604276121 | 0.545660079 | 0.914498996 |
| 1.099848554 | 0.60427442 | 0.54566121 | 0.914498996 |
| 1.139101272 | -0.604254917 | 0.545674174 | 0.914498996 |
| 0.105728038 | -0.604228753 | 0.545691567 | 0.914498996 |
| 0.50295951 | 0.604197418 | 0.545712397 | 0.914498996 |
| 1.543257834 | 0.604125504 | 0.545760204 | 0.914514697 |
| 1.128820604 | 0.604115655 | 0.545766752 | 0.914514697 |
| 0.664509792 | 0.603938775 | 0.545884348 | 0.914600019 |
| 0.286458611 | 0.603867835 | 0.545931515 | 0.914600019 |
| 1.588625551 | -0.603839783 | 0.545950167 | 0.914600019 |
| 0.782856948 | -0.603793662 | 0.545980833 | 0.914600019 |
| 3.240932929 | -0.603743963 | 0.546013881 | 0.914600019 |
| 0.245238758 | -0.60373967 | 0.546016735 | 0.914600019 |
| 0.220499284 | -0.603738043 | 0.546017817 | 0.914600019 |
| 0.316883212 | -0.603736899 | 0.546018578 | 0.914600019 |
| 0.5320854 | -0.603734571 | 0.546020126 | 0.914600019 |
| 0.42936987 | -0.603676311 | 0.546058866 | 0.914627231 |
| 1.152812058 | -0.603629429 | 0.546090043 | 0.914641769 |
| 0.356084578 | -0.603546368 | 0.546145279 | 0.914674177 |
| 0.409956647 | -0.603532675 | 0.546154385 | 0.914674177 |
| 2.037604021 | -0.603384046 | 0.546253233 | 0.914802041 |
| 0.198425971 | -0.603335372 | 0.546285606 | 0.914818575 |
| 0.473195297 | -0.603152554 | 0.546407207 | 0.914948232 |
| 3.228969089 | -0.603151306 | 0.546408038 | 0.914948232 |
| 0.386542616 | -0.603067671 | 0.546463672 | 0.914958977 |
| 2.66459924 | -0.603062963 | 0.546466804 | 0.914958977 |
| 0.341053772 | -0.602997693 | 0.546510224 | 0.914958977 |
| 0.341053772 | -0.602997693 | 0.546510224 | 0.914958977 |
| 0.17703033 | 0.602898509 | 0.546576208 | 0.914958977 |
| 2.622468605 | -0.602887856 | 0.546583295 | 0.914958977 |
| 0.377852922 | -0.602862704 | 0.546600029 | 0.914958977 |
| 0.096917421 | -0.602823247 | 0.54662628 | 0.914958977 |
| 0.217403155 | 0.602772345 | 0.546660146 | 0.914958977 |
| 0.139768259 | -0.602770736 | 0.546661217 | 0.914958977 |
| 0.15214319 | 0.602765262 | 0.546664859 | 0.914958977 |
| 0.358107023 | 0.602735742 | 0.5466845 | 0.914958977 |
| 0.385825438 | -0.602626279 | 0.546757334 | 0.915039938 |
| 0.828883905 | 0.602595393 | 0.546777886 | 0.915039938 |
| 0.162201403 | 0.602373993 | 0.546925218 | 0.915248827 |
| 1.301499883 | -0.602272599 | 0.546992697 | 0.915324076 |
| 2.636503784 | 0.602152532 | 0.547072609 | 0.915327824 |

| | | | |
| --- | --- | --- | --- |
| 0.312484355 | -0.602148191 | 0.547075499 | 0.915327824 |
| 0.238703163 | -0.60213297 | 0.54708563 | 0.915327824 |
| 0.272007524 | -0.602118388 | 0.547095335 | 0.915327824 |
| 0.614574616 | 0.602084343 | 0.547117996 | 0.915327824 |
| 0.481632346 | 0.602032898 | 0.547152239 | 0.915327824 |
| 1.471170889 | -0.602032466 | 0.547152527 | 0.915327824 |
| 0.318052838 | 0.601927079 | 0.547222678 | 0.915387465 |
| 2.625524961 | -0.601911262 | 0.547233207 | 0.915387465 |
| 0.240030512 | -0.601863974 | 0.547264687 | 0.915402462 |
| 3.226295858 | 0.601790704 | 0.547313464 | 0.915446388 |
| 0.162902532 | 0.601697443 | 0.547375552 | 0.915494097 |
| 0.216065627 | 0.601680217 | 0.547387021 | 0.915494097 |
| 1.080078626 | 0.601600628 | 0.547440011 | 0.91554506 |
| 1.713521419 | -0.601480321 | 0.547520115 | 0.91563457 |
| 2.629831356 | 0.6014526 | 0.547538573 | 0.91563457 |
| 0.226032944 | -0.601404355 | 0.547570698 | 0.915644403 |
| 0.57886807 | 0.601376129 | 0.547589494 | 0.915644403 |
| 0.289803898 | 0.601150951 | 0.54773945 | 0.915803247 |
| 0.303909946 | 0.601122998 | 0.547758066 | 0.915803247 |
| 0.258973039 | 0.601093726 | 0.547777562 | 0.915803247 |
| 0.578022149 | -0.601018645 | 0.547827568 | 0.915803247 |
| 1.28445824 | 0.600968046 | 0.547861269 | 0.915803247 |
| 0.149293102 | 0.600966196 | 0.547862502 | 0.915803247 |
| 0.139271292 | 0.600941151 | 0.547879183 | 0.915803247 |
| 0.288686051 | 0.600938991 | 0.547880622 | 0.915803247 |
| 0.368141233 | -0.600925302 | 0.54788974 | 0.915803247 |
| 0.152096984 | -0.600895284 | 0.547909734 | 0.915803247 |
| 0.252142883 | -0.600804582 | 0.547970152 | 0.915848128 |
| 0.079753868 | -0.600739937 | 0.548013215 | 0.915848128 |
| 0.295634592 | 0.600712082 | 0.54803177 | 0.915848128 |
| 0.228821263 | -0.600699542 | 0.548040124 | 0.915848128 |
| 0.322833557 | 0.600685897 | 0.548049214 | 0.915848128 |
| 0.444941251 | 0.600615417 | 0.548096167 | 0.915888947 |
| 1.614340173 | -0.600536808 | 0.548148538 | 0.915903099 |
| 0.466103368 | 0.600535078 | 0.54814969 | 0.915903099 |
| 0.237033445 | 0.600432177 | 0.548218249 | 0.915962483 |
| 3.235956987 | -0.600414109 | 0.548230287 | 0.915962483 |
| 2.652355327 | -0.60036987 | 0.548259763 | 0.91597409 |
| 0.141814415 | -0.600319016 | 0.548293648 | 0.915993061 |
| 1.527169868 | 0.600265745 | 0.548329144 | 0.916014723 |
| 0.285835058 | 0.600179788 | 0.548386423 | 0.916056847 |
| 1.196303425 | -0.600160282 | 0.548399421 | 0.916056847 |
| 0.140681021 | 0.600080206 | 0.548452784 | 0.916080476 |
| 0.238852527 | 0.600039065 | 0.548480201 | 0.916080476 |
| 2.601612838 | 0.600007565 | 0.548501194 | 0.916080476 |

| | | | |
|---|---|---|---|
| 1.611907538 | 0.600003816 | 0.548503692 | 0.916080476 |
| 2.72882181 | -0.599938298 | 0.548547358 | 0.916115772 |
| 0.346315299 | -0.599728712 | 0.54868705 | 0.916290642 |
| 1.994913105 | -0.599713577 | 0.548697138 | 0.916290642 |
| 0.599448954 | 0.599634494 | 0.548749853 | 0.9163332 |
| 0.186216526 | -0.599590825 | 0.548778964 | 0.9163332 |
| 0.067653132 | 0.599558954 | 0.548800209 | 0.9163332 |
| 2.057591657 | -0.599540106 | 0.548812774 | 0.9163332 |
| 1.057648946 | 0.599488056 | 0.548847472 | 0.916353504 |
| 2.623119771 | 0.599361154 | 0.548932076 | 0.916383643 |
| 0.119414655 | 0.599350048 | 0.54893948 | 0.916383643 |
| 0.608761655 | 0.599328117 | 0.548954102 | 0.916383643 |
| 1.621864437 | 0.599325751 | 0.548955679 | 0.916383643 |
| 0.166270441 | -0.599279841 | 0.548986288 | 0.916397114 |
| 0.20404011 | -0.599230585 | 0.54901913 | 0.916414311 |
| 0.104522117 | -0.598989947 | 0.549179588 | 0.916644513 |
| 2.026455668 | -0.598889091 | 0.549246847 | 0.916681173 |
| 0.185565775 | -0.598884253 | 0.549250073 | 0.916681173 |
| 0.318846837 | -0.598736662 | 0.549348505 | 0.916681173 |
| 1.654744917 | -0.598727999 | 0.549354283 | 0.916681173 |
| 3.238969551 | -0.598704206 | 0.549370152 | 0.916681173 |
| 3.231953969 | -0.598586449 | 0.549448694 | 0.916681173 |
| 1.563689218 | -0.598572628 | 0.549457913 | 0.916681173 |
| 0.450118407 | -0.598554443 | 0.549470043 | 0.916681173 |
| 0.287849582 | 0.59852597 | 0.549489036 | 0.916681173 |
| 0.250965442 | -0.598504027 | 0.549503673 | 0.916681173 |
| 0.471103693 | -0.598483958 | 0.549517059 | 0.916681173 |
| 2.067127801 | -0.598471145 | 0.549525607 | 0.916681173 |
| 0.455712736 | 0.598401232 | 0.549572244 | 0.916681173 |
| 1.052801598 | -0.598374589 | 0.549590018 | 0.916681173 |
| 0.172140802 | 0.598332903 | 0.549617826 | 0.916681173 |
| 0.101512932 | 0.598326937 | 0.549621806 | 0.916681173 |
| 0.169111529 | -0.598273021 | 0.549657775 | 0.916681173 |
| 0.173341274 | 0.598272641 | 0.549658029 | 0.916681173 |
| 0.949836455 | -0.598270855 | 0.54965922 | 0.916681173 |
| 2.065777143 | -0.598266119 | 0.54966238 | 0.916681173 |
| 0.62699808 | 0.598247171 | 0.549675021 | 0.916681173 |
| 0.335059045 | -0.598095325 | 0.54977633 | 0.916783295 |
| 0.164960221 | -0.598087794 | 0.549781354 | 0.916783295 |
| 0.353098961 | -0.598024852 | 0.549823351 | 0.916815411 |
| 3.233876134 | -0.597991338 | 0.549845713 | 0.916815411 |
| 1.24194519 | 0.597942339 | 0.549878408 | 0.916832327 |
| 1.125710352 | -0.597899688 | 0.549906868 | 0.916842181 |
| 0.281122619 | -0.597850306 | 0.54993982 | 0.916859524 |
| 0.449373374 | 0.597681501 | 0.550052471 | 0.916874676 |

| | | | |
| --- | --- | --- | --- |
| 0.123693018 | -0.597668388 | 0.550061222 | 0.916874676 |
| 0.300210193 | -0.597657382 | 0.550068568 | 0.916874676 |
| 0.119939929 | 0.597631186 | 0.550086051 | 0.916874676 |
| 0.335431988 | -0.597624886 | 0.550090255 | 0.916874676 |
| 1.138985096 | -0.597613197 | 0.550098057 | 0.916874676 |
| 0.387446798 | 0.597591748 | 0.550112372 | 0.916874676 |
| 0.198476124 | 0.59756636 | 0.550129316 | 0.916874676 |
| 2.647382801 | -0.597490087 | 0.550180223 | 0.916897068 |
| 2.044680676 | -0.597433611 | 0.550217919 | 0.916897068 |
| 0.468986748 | -0.597427502 | 0.550221997 | 0.916897068 |
| 0.363326523 | -0.597411082 | 0.550232957 | 0.916897068 |
| 0.504958701 | 0.597349531 | 0.550274042 | 0.916900289 |
| 0.277212396 | -0.597340615 | 0.550279993 | 0.916900289 |
| 0.66559202 | -0.597293847 | 0.550311212 | 0.91691473 |
| 3.238438199 | 0.597173613 | 0.550391474 | 0.916919172 |
| 0.168920049 | -0.59714125 | 0.550413079 | 0.916919172 |
| 0.116825794 | 0.597139418 | 0.550414302 | 0.916919172 |
| 0.75362208 | -0.597126266 | 0.550423083 | 0.916919172 |
| 0.362899598 | -0.597120941 | 0.550426638 | 0.916919172 |
| 0.172573432 | 0.596952235 | 0.550539271 | 0.917069227 |
| 3.235525987 | 0.596879206 | 0.550588031 | 0.917091399 |
| 0.064740755 | 0.596813651 | 0.550631803 | 0.917091399 |
| 0.17429294 | 0.596809093 | 0.550634846 | 0.917091399 |
| 0.375374007 | -0.596782306 | 0.550652732 | 0.917091399 |
| 0.412710594 | 0.596749293 | 0.550674777 | 0.917091399 |
| 0.326613151 | -0.596729611 | 0.550687919 | 0.917091399 |
| 2.042345952 | 0.596646499 | 0.550743419 | 0.917136635 |
| 1.580815469 | -0.596621376 | 0.550760197 | 0.917136635 |
| 0.204943155 | 0.596464177 | 0.550865178 | 0.917200811 |
| 1.093111307 | 0.596396594 | 0.550910315 | 0.917200811 |
| 0.219929171 | 0.596308727 | 0.550969002 | 0.917200811 |
| 1.18867909 | -0.596301409 | 0.55097389 | 0.917200811 |
| 0.80758895 | 0.596299251 | 0.550975331 | 0.917200811 |
| 0.281433402 | -0.596288728 | 0.55098236 | 0.917200811 |
| 0.486244256 | -0.59628479 | 0.55098499 | 0.917200811 |
| 0.541904987 | 0.596269483 | 0.550995214 | 0.917200811 |
| 0.31192992 | 0.596236551 | 0.551017211 | 0.917200811 |
| 2.089250652 | 0.596193564 | 0.551045925 | 0.917200811 |
| 1.703766584 | -0.596192128 | 0.551046884 | 0.917200811 |
| 0.552094093 | -0.596152251 | 0.551073521 | 0.917207599 |
| 0.482735006 | 0.596050527 | 0.551141473 | 0.917274459 |
| 0.146434743 | -0.59602457 | 0.551158813 | 0.917274459 |
| 1.219062312 | -0.59596387 | 0.551199363 | 0.917287328 |
| 0.203057019 | 0.595945452 | 0.551211668 | 0.917287328 |
| 0.258323916 | -0.595895543 | 0.551245011 | 0.91730527 |

| | | | |
|---|---|---|---|
| 1.536446656 | 0.595731355 | 0.551354708 | 0.917432211 |
| 3.235340234 | 0.59571382 | 0.551366424 | 0.917432211 |
| 2.205878411 | 0.59567489 | 0.551392436 | 0.917437947 |
| 0.296471853 | -0.595559055 | 0.551469837 | 0.917529182 |
| 1.50572078 | 0.595390242 | 0.551582647 | 0.917679321 |
| 3.241325307 | 0.595336057 | 0.551618859 | 0.917693025 |
| 1.693823457 | -0.595301482 | 0.551641966 | 0.917693025 |
| 1.185440633 | 0.595253756 | 0.551673862 | 0.917693025 |
| 0.167864214 | 0.595242825 | 0.551681168 | 0.917693025 |
| 1.583025858 | -0.595208802 | 0.551703907 | 0.917693305 |
| 1.542641536 | 0.595104773 | 0.551773438 | 0.917771414 |
| 2.09286239 | 0.594909082 | 0.551904246 | 0.917927177 |
| 0.30069274 | 0.59485907 | 0.551937679 | 0.917927177 |
| 0.273872659 | -0.594851158 | 0.551942968 | 0.917927177 |
| 0.276210949 | 0.594829582 | 0.551957391 | 0.917927177 |
| 0.585417531 | -0.594646709 | 0.552079651 | 0.918070721 |
| 0.562100514 | 0.594536879 | 0.552153084 | 0.918070721 |
| 0.301147134 | -0.594472668 | 0.552196018 | 0.918070721 |
| 1.530817918 | 0.594412712 | 0.552236109 | 0.918070721 |
| 0.182320123 | -0.59437756 | 0.552259614 | 0.918070721 |
| 2.092368671 | -0.594372323 | 0.552263116 | 0.918070721 |
| 0.172440238 | 0.5943691 | 0.552265271 | 0.918070721 |
| 2.119753039 | -0.594359393 | 0.552271762 | 0.918070721 |
| 0.170762653 | 0.594334325 | 0.552288525 | 0.918070721 |
| 0.339536134 | 0.594308249 | 0.552305962 | 0.918070721 |
| 2.57420841 | 0.594297881 | 0.552312895 | 0.918070721 |
| 1.135727239 | 0.594265207 | 0.552334746 | 0.918070721 |
| 2.05971705 | -0.594261463 | 0.55233725 | 0.918070721 |
| 0.450446725 | -0.594089618 | 0.552452174 | 0.918207953 |
| 2.109514276 | 0.59406375 | 0.552469475 | 0.918207953 |
| 1.619724905 | -0.594036705 | 0.552487563 | 0.918207953 |
| 1.183264736 | 0.593945782 | 0.552548377 | 0.918256582 |
| 3.233938437 | -0.593925424 | 0.552561994 | 0.918256582 |
| 3.240790939 | 0.593811484 | 0.552638207 | 0.91831998 |
| 0.652569675 | -0.593741092 | 0.552685295 | 0.91831998 |
| 1.588511973 | -0.593625038 | 0.552762931 | 0.91831998 |
| 1.158845213 | 0.593623313 | 0.552764085 | 0.91831998 |
| 0.295304918 | 0.593601645 | 0.552778581 | 0.91831998 |
| 3.230264074 | -0.593522438 | 0.552831571 | 0.91831998 |
| 0.371217758 | -0.593503774 | 0.552844058 | 0.91831998 |
| 0.149051845 | 0.593495148 | 0.552849829 | 0.91831998 |
| 0.78856798 | 0.593476173 | 0.552862524 | 0.91831998 |
| 0.582126624 | 0.593387245 | 0.552922023 | 0.91831998 |
| 0.743253657 | 0.593373737 | 0.552931061 | 0.91831998 |
| 2.682617919 | 0.593356328 | 0.552942709 | 0.91831998 |

| | | | |
|---|---|---|---|
| 0.577939571 | 0.593255498 | 0.553010177 | 0.91831998 |
| 0.087224532 | 0.593247735 | 0.553015371 | 0.91831998 |
| 1.634285928 | 0.59319663 | 0.553049567 | 0.91831998 |
| 0.242430079 | 0.593165558 | 0.55307036 | 0.91831998 |
| 0.286654156 | -0.59315853 | 0.553075063 | 0.91831998 |
| 0.198966976 | 0.593155048 | 0.553077393 | 0.91831998 |
| 2.089443351 | -0.593153091 | 0.553078703 | 0.91831998 |
| 2.676348439 | -0.593151207 | 0.553079964 | 0.91831998 |
| 0.648738098 | 0.593009809 | 0.553174588 | 0.91831998 |
| 1.678512671 | -0.592986173 | 0.553190406 | 0.91831998 |
| 0.637895402 | -0.592983426 | 0.553192244 | 0.91831998 |
| 2.051971076 | 0.592966029 | 0.553203887 | 0.91831998 |
| 0.33732663 | 0.592963806 | 0.553205375 | 0.91831998 |
| 0.476564489 | 0.592944936 | 0.553218004 | 0.91831998 |
| 0.881517232 | 0.592934677 | 0.55322487 | 0.91831998 |
| 1.707112547 | -0.592850515 | 0.553281198 | 0.91831998 |
| 0.356548226 | 0.592715502 | 0.553371565 | 0.91831998 |
| 0.24368605 | 0.592656918 | 0.553410779 | 0.91831998 |
| 0.150740699 | -0.592652417 | 0.553413792 | 0.91831998 |
| 1.580041423 | -0.592592845 | 0.553453669 | 0.91831998 |
| 0.313676327 | -0.592549273 | 0.553482836 | 0.91831998 |
| 0.682521894 | 0.59252044 | 0.553502137 | 0.91831998 |
| 0.32112151 | 0.592509217 | 0.55350965 | 0.91831998 |
| 1.159609894 | -0.592493813 | 0.553519962 | 0.91831998 |
| 1.066221926 | 0.592424538 | 0.553566339 | 0.91831998 |
| 2.050218257 | 0.59236354 | 0.553607176 | 0.91831998 |
| 2.075588651 | 0.59234183 | 0.55362171 | 0.91831998 |
| 0.715513771 | -0.592299201 | 0.553650251 | 0.91831998 |
| 0.459208697 | 0.592290639 | 0.553655983 | 0.91831998 |
| 0.517364657 | -0.592290571 | 0.553656029 | 0.91831998 |
| 0.373140179 | 0.592237295 | 0.553691699 | 0.91831998 |
| 3.231066 | 0.592188013 | 0.553724695 | 0.91831998 |
| 0.334674543 | -0.592182463 | 0.553728412 | 0.91831998 |
| 0.133165247 | -0.592170629 | 0.553736335 | 0.91831998 |
| 1.601921903 | 0.592136698 | 0.553759054 | 0.91831998 |
| 0.526499273 | -0.592053792 | 0.553814568 | 0.91831998 |
| 1.019716379 | 0.591996436 | 0.553852975 | 0.91831998 |
| 2.032367717 | -0.591940752 | 0.553890264 | 0.91831998 |
| 0.172303619 | 0.591936568 | 0.553893065 | 0.91831998 |
| 0.342158153 | 0.591899158 | 0.553918118 | 0.91831998 |
| 0.674289822 | 0.591831914 | 0.55396315 | 0.91831998 |
| 1.610263835 | -0.59179494 | 0.553987912 | 0.91831998 |
| 0.368557153 | -0.591772094 | 0.554003212 | 0.91831998 |
| 0.491443235 | -0.591711569 | 0.554043748 | 0.91831998 |
| 0.303093545 | 0.591695302 | 0.554054643 | 0.91831998 |

| | | | |
|---|---|---|---|
| 0.57778804 | -0.591629643 | 0.554098619 | 0.91831998 |
| 0.312543442 | -0.591612595 | 0.554110038 | 0.91831998 |
| 0.605812988 | -0.591606038 | 0.55411443 | 0.91831998 |
| 0.281763646 | 0.591586043 | 0.554127822 | 0.91831998 |
| 0.430058266 | -0.591545875 | 0.554154727 | 0.91831998 |
| 1.576079058 | -0.591524262 | 0.554169204 | 0.91831998 |
| 0.399728547 | -0.591438606 | 0.55422658 | 0.91831998 |
| 0.576629975 | -0.591385598 | 0.554262088 | 0.91831998 |
| 2.537681864 | -0.591357886 | 0.554280652 | 0.91831998 |
| 3.233912981 | 0.59134208 | 0.55429124 | 0.91831998 |
| 0.410501885 | -0.591340396 | 0.554292368 | 0.91831998 |
| 0.757631882 | -0.591295514 | 0.554322435 | 0.91831998 |
| 0.654477675 | 0.591243155 | 0.554357511 | 0.91831998 |
| 0.204165546 | -0.591226963 | 0.554368359 | 0.91831998 |
| 0.254578613 | -0.591159995 | 0.554413225 | 0.91831998 |
| 0.328239777 | 0.591127817 | 0.554434783 | 0.91831998 |
| 0.125634209 | 0.591107958 | 0.554448088 | 0.91831998 |
| 1.704994977 | 0.591087264 | 0.554461953 | 0.91831998 |
| 0.49124243 | 0.591067424 | 0.554475246 | 0.91831998 |
| 1.054716393 | 0.591053029 | 0.554484891 | 0.91831998 |
| 0.109071329 | -0.591020553 | 0.55450665 | 0.91831998 |
| 0.508425464 | -0.591007596 | 0.554515331 | 0.91831998 |
| 1.04548555 | 0.590996175 | 0.554522984 | 0.91831998 |
| 1.04548555 | 0.590996175 | 0.554522984 | 0.91831998 |
| 0.704650786 | 0.590923517 | 0.554571668 | 0.91831998 |
| 0.371806106 | 0.590918025 | 0.554575348 | 0.91831998 |
| 0.51645102 | 0.590907814 | 0.55458219 | 0.91831998 |
| 3.233268782 | 0.590844154 | 0.554624847 | 0.91831998 |
| 0.212656147 | 0.590835621 | 0.554630565 | 0.91831998 |
| 0.276256237 | 0.590821874 | 0.554639777 | 0.91831998 |
| 3.237833813 | -0.590695575 | 0.554724414 | 0.91831998 |
| 0.18417105 | 0.590636058 | 0.554764299 | 0.91831998 |
| 0.633947482 | 0.590615447 | 0.554778112 | 0.91831998 |
| 1.084673837 | -0.590587316 | 0.554796966 | 0.91831998 |
| 1.02734141 | 0.590568766 | 0.554809398 | 0.91831998 |
| 0.673601109 | 0.590449183 | 0.554889545 | 0.91831998 |
| 0.442224111 | -0.590389361 | 0.554929642 | 0.91831998 |
| 1.009610216 | 0.590312949 | 0.554980859 | 0.91831998 |
| 0.584743398 | -0.590288207 | 0.554997444 | 0.91831998 |
| 0.377984732 | 0.590285798 | 0.554999059 | 0.91831998 |
| 1.066062862 | -0.590226169 | 0.55503903 | 0.91831998 |
| 1.066062862 | -0.590226169 | 0.55503903 | 0.91831998 |
| 0.242543609 | 0.590216542 | 0.555045484 | 0.91831998 |
| 0.700630336 | -0.590194153 | 0.555060492 | 0.91831998 |
| 2.106994436 | 0.590193027 | 0.555061246 | 0.91831998 |

| | | | |
|---|---|---|---|
| 0.46686488 | -0.590105511 | 0.555119914 | 0.91831998 |
| 1.210564948 | 0.590055143 | 0.555153681 | 0.91831998 |
| 3.237657777 | 0.590028357 | 0.555171638 | 0.91831998 |
| 0.286741602 | -0.58999956 | 0.555190944 | 0.91831998 |
| 2.654665911 | 0.589978127 | 0.555205314 | 0.91831998 |
| 0.097198343 | 0.589898264 | 0.555258858 | 0.91831998 |
| 0.647238089 | 0.589860549 | 0.555284145 | 0.91831998 |
| 0.118543571 | 0.58985004 | 0.555291191 | 0.91831998 |
| 0.655399923 | 0.58984665 | 0.555293464 | 0.91831998 |
| 1.561479762 | -0.589804953 | 0.555321421 | 0.91831998 |
| 0.122446493 | 0.589738044 | 0.555366285 | 0.91831998 |
| 1.480298415 | 0.589738035 | 0.555366291 | 0.91831998 |
| 1.480298415 | 0.589738035 | 0.555366291 | 0.91831998 |
| 0.079092314 | -0.589733345 | 0.555369436 | 0.91831998 |
| 0.46734348 | -0.589701401 | 0.555390856 | 0.91831998 |
| 0.723331252 | 0.589639197 | 0.555432567 | 0.91831998 |
| 1.668265472 | -0.589496975 | 0.555527941 | 0.91831998 |
| 1.564137654 | -0.589491902 | 0.555531343 | 0.91831998 |
| 0.432429771 | 0.589473058 | 0.55554398 | 0.91831998 |
| 0.146890963 | -0.589469795 | 0.555546169 | 0.91831998 |
| 3.243003537 | -0.589450713 | 0.555558966 | 0.91831998 |
| 0.166784642 | 0.589341855 | 0.555631973 | 0.91831998 |
| 2.611096324 | 0.589311463 | 0.555652357 | 0.91831998 |
| 0.363003299 | -0.589310269 | 0.555653157 | 0.91831998 |
| 0.351663253 | 0.589268454 | 0.555681203 | 0.91831998 |
| 0.502747614 | -0.589241291 | 0.555699422 | 0.91831998 |
| 1.640024776 | 0.589240103 | 0.555700219 | 0.91831998 |
| 2.093752705 | 0.589174674 | 0.555744105 | 0.91831998 |
| 0.505529066 | 0.589127591 | 0.555775686 | 0.91831998 |
| 0.288944883 | 0.589126191 | 0.555776625 | 0.91831998 |
| 1.125372664 | -0.589086769 | 0.555803068 | 0.91831998 |
| 0.349856718 | -0.589081766 | 0.555806425 | 0.91831998 |
| 0.220455573 | 0.588987224 | 0.555869844 | 0.91831998 |
| 0.363180514 | -0.588952171 | 0.555893359 | 0.91831998 |
| 0.153567452 | 0.588931299 | 0.555907361 | 0.91831998 |
| 1.094702631 | -0.588844392 | 0.555965664 | 0.91831998 |
| 2.701483178 | -0.588826876 | 0.555977415 | 0.91831998 |
| 0.379392909 | -0.588809481 | 0.555989085 | 0.91831998 |
| 1.298942236 | 0.588803672 | 0.555992983 | 0.91831998 |
| 1.529374336 | -0.588758797 | 0.556023089 | 0.91831998 |
| 0.305141315 | -0.588757976 | 0.55602364 | 0.91831998 |
| 0.183957941 | 0.588737832 | 0.556037155 | 0.91831998 |
| 0.223859129 | 0.588722905 | 0.55604717 | 0.91831998 |
| 0.131056143 | -0.588678976 | 0.556076644 | 0.91831998 |
| 0.983904351 | 0.58866443 | 0.556086403 | 0.91831998 |

| | | | |
|---|---|---|---|
| 3.235845004 | 0.588651764 | 0.556094902 | 0.91831998 |
| 2.721174214 | -0.588627106 | 0.556111447 | 0.91831998 |
| 3.238344201 | -0.588584163 | 0.556140261 | 0.91831998 |
| 0.596413274 | 0.588545152 | 0.556166437 | 0.91831998 |
| 2.669766108 | -0.588503865 | 0.55619414 | 0.91831998 |
| 3.234698968 | -0.588451429 | 0.556229326 | 0.91831998 |
| 0.348422871 | -0.588448779 | 0.556231104 | 0.91831998 |
| 0.350261526 | -0.588428288 | 0.556244855 | 0.91831998 |
| 0.145037649 | 0.588420849 | 0.556249847 | 0.91831998 |
| 2.666274877 | 0.588411472 | 0.55625614 | 0.91831998 |
| 0.322174826 | -0.588345946 | 0.556300111 | 0.91831998 |
| 2.598879345 | 0.588343317 | 0.556301876 | 0.91831998 |
| 0.350360688 | -0.588334891 | 0.556307531 | 0.91831998 |
| 0.147753645 | 0.588321679 | 0.556316397 | 0.91831998 |
| 0.436961917 | 0.588290486 | 0.55633733 | 0.91831998 |
| 0.648532368 | 0.588277705 | 0.556345908 | 0.91831998 |
| 0.24536526 | 0.588258355 | 0.556358894 | 0.91831998 |
| 0.28107461 | -0.588198006 | 0.556399396 | 0.91831998 |
| 1.528600097 | 0.588190168 | 0.556404656 | 0.91831998 |
| 1.594147931 | -0.588153851 | 0.55642903 | 0.91831998 |
| 0.290008817 | -0.588144827 | 0.556435087 | 0.91831998 |
| 3.237347987 | 0.58813742 | 0.556440058 | 0.91831998 |
| 1.592686497 | 0.588129515 | 0.556445364 | 0.91831998 |
| 0.312698586 | 0.588104092 | 0.556462426 | 0.91831998 |
| 0.607705818 | 0.587960863 | 0.556558563 | 0.918441352 |
| 0.319263665 | -0.587788751 | 0.556674096 | 0.918594723 |
| 0.217119117 | 0.587668971 | 0.556754507 | 0.918690127 |
| 0.180081913 | -0.587552631 | 0.556832614 | 0.918709201 |
| 0.140295779 | -0.587533405 | 0.556845522 | 0.918709201 |
| 0.847639228 | -0.587510395 | 0.556860971 | 0.918709201 |
| 3.24302034 | -0.587487582 | 0.556876288 | 0.918709201 |
| 2.029576361 | -0.587473367 | 0.556885832 | 0.918709201 |
| 0.305433829 | -0.587449821 | 0.556901642 | 0.918709201 |
| 3.246001166 | -0.587363118 | 0.556959858 | 0.918767961 |
| 0.187978241 | -0.587217818 | 0.557057427 | 0.918891629 |
| 1.571722938 | -0.587146642 | 0.557105224 | 0.918896956 |
| 0.984179144 | 0.587145699 | 0.557105858 | 0.918896956 |
| 1.064438792 | 0.58702031 | 0.557190066 | 0.918957187 |
| 0.539424986 | 0.587007962 | 0.557198359 | 0.918957187 |
| 0.116046279 | 0.586926258 | 0.557253234 | 0.918957187 |
| 3.239937177 | 0.586896248 | 0.55727339 | 0.918957187 |
| 1.396185842 | -0.586828851 | 0.557318658 | 0.918957187 |
| 1.539628681 | 0.586821588 | 0.557323536 | 0.918957187 |
| 3.231808632 | -0.5868014 | 0.557337096 | 0.918957187 |
| 0.219403864 | 0.586737921 | 0.557379736 | 0.918957187 |

| | | | |
|---|---|---|---|
| 0.587094663 | -0.586725446 | 0.557388115 | 0.918957187 |
| 1.099600756 | 0.586723383 | 0.557389501 | 0.918957187 |
| 0.242537065 | -0.586666728 | 0.557427558 | 0.918957187 |
| 0.722018492 | -0.586643864 | 0.557442917 | 0.918957187 |
| 0.349226806 | -0.586622672 | 0.557457152 | 0.918957187 |
| 0.772731393 | 0.586620213 | 0.557458804 | 0.918957187 |
| 0.449930546 | -0.586541215 | 0.557511874 | 0.91900741 |
| 2.005073797 | 0.586469393 | 0.557560124 | 0.919034636 |
| 0.286155286 | -0.586449336 | 0.557573599 | 0.919034636 |
| 1.30844319 | 0.586386125 | 0.557616066 | 0.919043989 |
| 1.576549507 | 0.586344795 | 0.557643834 | 0.919043989 |
| 0.320353461 | 0.586311667 | 0.557666092 | 0.919043989 |
| 3.233910934 | -0.586231383 | 0.557720035 | 0.919043989 |
| 2.649480335 | -0.586114554 | 0.557798536 | 0.919043989 |
| 2.095838272 | 0.586008396 | 0.557869873 | 0.919043989 |
| 2.669812616 | -0.586002201 | 0.557874036 | 0.919043989 |
| 3.231790946 | -0.58590776 | 0.557937502 | 0.919043989 |
| 0.374378067 | -0.58590533 | 0.557939135 | 0.919043989 |
| 1.168706195 | -0.585888219 | 0.557950635 | 0.919043989 |
| 0.382139608 | 0.58587327 | 0.557960681 | 0.919043989 |
| 0.801699243 | -0.58586793 | 0.55796427 | 0.919043989 |
| 2.607451794 | -0.585861086 | 0.557968869 | 0.919043989 |
| 2.090802266 | -0.585848495 | 0.557977331 | 0.919043989 |
| 0.272527425 | 0.585783512 | 0.558021005 | 0.919043989 |
| 1.142969829 | -0.585753743 | 0.558041013 | 0.919043989 |
| 1.086857512 | -0.585753262 | 0.558041336 | 0.919043989 |
| 0.301426901 | 0.585731836 | 0.558055737 | 0.919043989 |
| 1.62134151 | 0.585689511 | 0.558084184 | 0.919043989 |
| 0.217787231 | -0.585668454 | 0.558098337 | 0.919043989 |
| 0.537806539 | 0.58563851 | 0.558118464 | 0.919043989 |
| 2.736221651 | -0.585598905 | 0.558145085 | 0.919043989 |
| 1.215826159 | -0.585589462 | 0.558151432 | 0.919043989 |
| 0.627870162 | -0.585577334 | 0.558159584 | 0.919043989 |
| 0.707656406 | 0.585567207 | 0.558166391 | 0.919043989 |
| 0.411434487 | 0.585540231 | 0.558184524 | 0.919043989 |
| 3.234557672 | -0.585486832 | 0.558220418 | 0.919043989 |
| 0.126257068 | 0.585484952 | 0.558221682 | 0.919043989 |
| 1.150999545 | -0.585465443 | 0.558234796 | 0.919043989 |
| 0.312216575 | 0.58537031 | 0.558298748 | 0.919112058 |
| 1.18936633 | 0.585141727 | 0.558452423 | 0.919306084 |
| 0.140764703 | 0.585046033 | 0.558516764 | 0.919306084 |
| 1.043667524 | -0.585028884 | 0.558528295 | 0.919306084 |
| 0.551252107 | -0.584997885 | 0.558549139 | 0.919306084 |
| 1.540423005 | -0.584975555 | 0.558564154 | 0.919306084 |
| 0.153649999 | -0.584964094 | 0.55857186 | 0.919306084 |

| | | | |
|---|---|---|---|
| 2.121986116 | -0.584959602 | 0.558574881 | 0.919306084 |
| 2.06657215 | -0.584923413 | 0.558599215 | 0.919308921 |
| 0.629305667 | -0.584863953 | 0.558639198 | 0.919323062 |
| 1.066720202 | -0.584840461 | 0.558654996 | 0.919323062 |
| 0.176576792 | 0.584796209 | 0.558684754 | 0.919323062 |
| 0.346633478 | -0.584776137 | 0.558698252 | 0.919323062 |
| 0.556255208 | 0.584676986 | 0.558764932 | 0.91933209 |
| 0.789790715 | -0.584646009 | 0.558785764 | 0.91933209 |
| 1.075739563 | -0.584626044 | 0.558799192 | 0.91933209 |
| 0.831311794 | -0.584625208 | 0.558799754 | 0.91933209 |
| 2.047455466 | 0.584599869 | 0.558816795 | 0.91933209 |
| 2.012036532 | -0.58452761 | 0.558865395 | 0.919374843 |
| 2.037909054 | 0.584453894 | 0.558914977 | 0.919394455 |
| 0.362854146 | -0.584442644 | 0.558922543 | 0.919394455 |
| 1.066729709 | 0.584394057 | 0.558955224 | 0.919403868 |
| 2.648323327 | -0.5843669 | 0.558973491 | 0.919403868 |
| 0.574569191 | -0.584290807 | 0.559024676 | 0.919450861 |
| 0.403729892 | 0.584180992 | 0.559098549 | 0.919494959 |
| 2.515389786 | 0.584163692 | 0.559110187 | 0.919494959 |
| 0.311501766 | 0.584123382 | 0.559137305 | 0.919494959 |
| 1.016977254 | 0.58408059 | 0.559166093 | 0.919494959 |
| 0.09458191 | 0.584067717 | 0.559174754 | 0.919494959 |
| 0.112734504 | 0.584049247 | 0.55918718 | 0.919494959 |
| 0.375012976 | 0.583868945 | 0.559308488 | 0.919527813 |
| 2.664960941 | -0.583808512 | 0.559349151 | 0.919527813 |
| 1.608631007 | -0.583806988 | 0.559350176 | 0.919527813 |
| 0.180628837 | -0.583799191 | 0.559355423 | 0.919527813 |
| 0.592324675 | 0.583751793 | 0.559387315 | 0.919527813 |
| 0.472612972 | 0.583748082 | 0.559389813 | 0.919527813 |
| 2.655264819 | 0.583739698 | 0.559395454 | 0.919527813 |
| 0.41151937 | -0.583718921 | 0.559409435 | 0.919527813 |
| 0.441483783 | -0.583717034 | 0.559410705 | 0.919527813 |
| 0.263730733 | -0.583481231 | 0.559569388 | 0.91970693 |
| 1.638463739 | -0.58327626 | 0.559707341 | 0.91970693 |
| 1.169240917 | 0.583274166 | 0.559708751 | 0.91970693 |
| 0.20567341 | -0.583241177 | 0.559730955 | 0.91970693 |
| 0.820639937 | -0.583224257 | 0.559742344 | 0.91970693 |
| 1.567676459 | 0.583119545 | 0.559812827 | 0.91970693 |
| 1.539028744 | -0.583096861 | 0.559828097 | 0.91970693 |
| 0.151224323 | -0.583069261 | 0.559846676 | 0.91970693 |
| 1.594523524 | -0.583069088 | 0.559846792 | 0.91970693 |
| 3.232006852 | -0.583052423 | 0.55985801 | 0.91970693 |
| 0.512855584 | 0.583040879 | 0.559865782 | 0.91970693 |
| 3.231916657 | -0.583039093 | 0.559866984 | 0.91970693 |
| 0.402125013 | 0.583010302 | 0.559886365 | 0.91970693 |

| | | | |
|---|---|---|---|
| 0.327049846 | 0.582989071 | 0.559900658 | 0.91970693 |
| 0.325774034 | -0.582938276 | 0.559934853 | 0.91970693 |
| 0.638005732 | -0.582867986 | 0.559982173 | 0.91970693 |
| 0.410857216 | 0.582705485 | 0.56009158 | 0.91970693 |
| 0.733496098 | -0.582696203 | 0.56009783 | 0.91970693 |
| 0.123554476 | -0.5826805 | 0.560108403 | 0.91970693 |
| 2.062084425 | -0.582673803 | 0.560112912 | 0.91970693 |
| 0.094753404 | -0.58267087 | 0.560114886 | 0.91970693 |
| 0.552655384 | -0.582661311 | 0.560121323 | 0.91970693 |
| 0.510616811 | 0.582644683 | 0.560132519 | 0.91970693 |
| 0.452111003 | 0.582634108 | 0.560139639 | 0.91970693 |
| 1.593944712 | -0.582574181 | 0.560179991 | 0.91970693 |
| 1.655680306 | 0.582548779 | 0.560197095 | 0.91970693 |
| 1.655680306 | 0.582548779 | 0.560197095 | 0.91970693 |
| 2.074584096 | -0.582540651 | 0.560202568 | 0.91970693 |
| 0.101724348 | -0.582412539 | 0.560288838 | 0.91970693 |
| 0.389381891 | 0.582377107 | 0.560312698 | 0.91970693 |
| 0.437197138 | 0.582370774 | 0.560316963 | 0.91970693 |
| 0.240293276 | -0.582295349 | 0.560367758 | 0.91970693 |
| 3.228259592 | 0.582273228 | 0.560382655 | 0.91970693 |
| 0.358260207 | -0.582253981 | 0.560395618 | 0.91970693 |
| 1.383607724 | 0.582221703 | 0.560417357 | 0.91970693 |
| 0.704207969 | -0.582214991 | 0.560421877 | 0.91970693 |
| 0.078803409 | -0.58220628 | 0.560427744 | 0.91970693 |
| 0.677727265 | -0.582102096 | 0.560497914 | 0.91970693 |
| 0.218962011 | 0.582093689 | 0.560503576 | 0.91970693 |
| 0.282442411 | -0.582072449 | 0.560517882 | 0.91970693 |
| 3.227952019 | 0.582043043 | 0.560537689 | 0.91970693 |
| 0.148345192 | 0.581989183 | 0.560573967 | 0.91970693 |
| 1.10174356 | -0.581969781 | 0.560587036 | 0.91970693 |
| 1.131767581 | 0.581922542 | 0.560618856 | 0.91970693 |
| 0.148667323 | 0.581913383 | 0.560625025 | 0.91970693 |
| 0.137860337 | 0.581912895 | 0.560625354 | 0.91970693 |
| 0.314862479 | 0.581906893 | 0.560629397 | 0.91970693 |
| 0.079357305 | 0.581896944 | 0.560636099 | 0.91970693 |
| 3.227995045 | 0.581863841 | 0.560658398 | 0.91970693 |
| 2.087901973 | 0.581852838 | 0.56066581 | 0.91970693 |
| 0.496107431 | 0.581821272 | 0.560687074 | 0.91970693 |
| 2.009165722 | 0.581808106 | 0.560695943 | 0.91970693 |
| 1.634109809 | 0.581600845 | 0.560835574 | 0.91977666 |
| 1.08570088 | 0.581585473 | 0.56084593 | 0.91977666 |
| 0.145774801 | -0.581570945 | 0.560855718 | 0.91977666 |
| 0.35945627 | 0.581558266 | 0.560864261 | 0.91977666 |
| 0.382645275 | -0.581558098 | 0.560864374 | 0.91977666 |
| 1.162553118 | -0.581543532 | 0.560874188 | 0.91977666 |

| | | | |
|---|---|---|---|
| 0.489645063 | 0.581481482 | 0.560915995 | 0.919781577 |
| 0.509972576 | 0.58147193 | 0.560922431 | 0.919781577 |
| 0.155562451 | -0.581253918 | 0.561069334 | 0.919851791 |
| 0.477069588 | -0.5812511 | 0.561071233 | 0.919851791 |
| 0.544164681 | -0.581227331 | 0.56108725 | 0.919851791 |
| 0.349418332 | 0.581202375 | 0.561104067 | 0.919851791 |
| 0.5404198 | -0.581196039 | 0.561108337 | 0.919851791 |
| 0.107611241 | 0.581162269 | 0.561131095 | 0.919851791 |
| 2.669142607 | -0.58107409 | 0.56119052 | 0.919851791 |
| 0.20513375 | -0.581073023 | 0.56119124 | 0.919851791 |
| 1.615098655 | 0.58106108 | 0.561199288 | 0.919851791 |
| 0.159749633 | 0.581037879 | 0.561214925 | 0.919851791 |
| 0.419996374 | 0.581013705 | 0.561231217 | 0.919851791 |
| 2.699951258 | -0.58100551 | 0.56123674 | 0.919851791 |
| 2.122224706 | 0.580971021 | 0.561259984 | 0.919852807 |
| 0.188142172 | 0.580895494 | 0.561310889 | 0.919882849 |
| 0.17811875 | -0.580870205 | 0.561327935 | 0.919882849 |
| 0.191527806 | 0.580843122 | 0.561346189 | 0.919882849 |
| 0.282635933 | -0.580733552 | 0.561420045 | 0.919966798 |
| 1.176838063 | 0.580667615 | 0.561464493 | 0.919968957 |
| 0.141228118 | 0.580650016 | 0.561476355 | 0.919968957 |
| 0.464383163 | -0.580630897 | 0.561489244 | 0.919968957 |
| 0.541122858 | 0.580225443 | 0.561762598 | 0.920314579 |
| 0.451838744 | -0.580187258 | 0.561788346 | 0.920314579 |
| 0.098439804 | -0.58012477 | 0.561830481 | 0.920314579 |
| 0.466232872 | 0.580095977 | 0.561849896 | 0.920314579 |
| 0.609266446 | -0.580086504 | 0.561856284 | 0.920314579 |
| 0.495372506 | 0.580066329 | 0.561869889 | 0.920314579 |
| 2.06463878 | -0.580062476 | 0.561872487 | 0.920314579 |
| 0.282884947 | -0.580009416 | 0.561908268 | 0.920314579 |
| 0.32205314 | -0.579994491 | 0.561918333 | 0.920314579 |
| 0.15745869 | 0.579977064 | 0.561930085 | 0.920314579 |
| 0.123012529 | -0.57994875 | 0.561949179 | 0.920314579 |
| 0.22512609 | 0.579852089 | 0.562014368 | 0.920384265 |
| 1.053102552 | 0.579814603 | 0.562039649 | 0.920388596 |
| 1.082876181 | 0.5797021 | 0.562115527 | 0.920444998 |
| 0.121125017 | 0.579672395 | 0.562135562 | 0.920444998 |
| 0.383904391 | -0.579662483 | 0.562142248 | 0.920444998 |
| 0.609209642 | 0.579629275 | 0.562164647 | 0.920444998 |
| 0.243227901 | -0.579592558 | 0.562189413 | 0.920448482 |
| 3.227840783 | 0.57951238 | 0.562243495 | 0.920464126 |
| 0.661971913 | -0.57949992 | 0.562251901 | 0.920464126 |
| 0.320260656 | -0.579464016 | 0.56227612 | 0.920464126 |
| 0.427135673 | -0.579444145 | 0.562289525 | 0.920464126 |
| 3.229869736 | 0.579375608 | 0.562335759 | 0.920467734 |

| | | | |
|---|---|---|---|
| 0.408450572 | 0.579373758 | 0.562337007 | 0.920467734 |
| 1.123345543 | 0.579302186 | 0.562385291 | 0.920509708 |
| 0.365315232 | -0.579179895 | 0.562467795 | 0.92060769 |
| 0.474523438 | -0.579126061 | 0.562504117 | 0.920630077 |
| 0.305807763 | 0.579004696 | 0.562586005 | 0.920631298 |
| 0.664945153 | -0.578988586 | 0.562596875 | 0.920631298 |
| 0.479804464 | -0.578950048 | 0.562622878 | 0.920631298 |
| 0.250326199 | -0.578898734 | 0.562657504 | 0.920631298 |
| 0.558967898 | -0.578898678 | 0.562657542 | 0.920631298 |
| 0.333830643 | 0.578868719 | 0.562677758 | 0.920631298 |
| 0.54759757 | 0.57879492 | 0.56272756 | 0.920631298 |
| 0.214654062 | -0.578765915 | 0.562747133 | 0.920631298 |
| 3.233983213 | 0.578757023 | 0.562753134 | 0.920631298 |
| 2.678392576 | -0.578754356 | 0.562754934 | 0.920631298 |
| 0.613326855 | -0.578721978 | 0.562776784 | 0.920631298 |
| 1.553653371 | -0.578628857 | 0.562839629 | 0.920631298 |
| 1.633316418 | -0.578600458 | 0.562858795 | 0.920631298 |
| 0.616832645 | -0.578595865 | 0.562861896 | 0.920631298 |
| 1.642512969 | 0.578594132 | 0.562863065 | 0.920631298 |
| 0.180031691 | -0.578514266 | 0.562916969 | 0.920631298 |
| 1.620175305 | -0.578495562 | 0.562929593 | 0.920631298 |
| 0.448882214 | 0.578476985 | 0.562942131 | 0.920631298 |
| 0.270505392 | 0.578473899 | 0.562944214 | 0.920631298 |
| 2.642610714 | -0.578426619 | 0.562976127 | 0.920631298 |
| 2.592905425 | 0.578420329 | 0.562980372 | 0.920631298 |
| 3.233330391 | 0.578205475 | 0.563125403 | 0.920706901 |
| 0.458258318 | 0.578203628 | 0.56312665 | 0.920706901 |
| 0.224161201 | -0.578158281 | 0.563157262 | 0.920706901 |
| 0.198337958 | 0.578143503 | 0.563167239 | 0.920706901 |
| 1.613121115 | 0.578112917 | 0.563187887 | 0.920706901 |
| 0.297252665 | 0.578074418 | 0.563213878 | 0.920706901 |
| 0.594594548 | 0.578015872 | 0.563253404 | 0.920706901 |
| 0.22477309 | 0.577980259 | 0.563277447 | 0.920706901 |
| 0.246514967 | 0.577963548 | 0.56328873 | 0.920706901 |
| 0.075071041 | 0.577932852 | 0.563309455 | 0.920706901 |
| 0.471823544 | -0.577900733 | 0.56333114 | 0.920706901 |
| 1.599736174 | -0.577824013 | 0.563382942 | 0.920706901 |
| 0.319650226 | -0.577742253 | 0.563438148 | 0.920706901 |
| 1.058242094 | 0.577699549 | 0.563466984 | 0.920706901 |
| 1.155157548 | 0.577698609 | 0.563467619 | 0.920706901 |
| 3.231593555 | -0.577670295 | 0.563486738 | 0.920706901 |
| 1.265811528 | -0.577654033 | 0.563497719 | 0.920706901 |
| 0.171401575 | -0.577625546 | 0.563516956 | 0.920706901 |
| 0.101304776 | 0.577596991 | 0.563536239 | 0.920706901 |
| 0.300444914 | 0.577575841 | 0.563550521 | 0.920706901 |

| | | | |
|---|---|---|---|
| 0.661763936 | -0.577547462 | 0.563569686 | 0.920706901 |
| 0.131253489 | -0.577530419 | 0.563581196 | 0.920706901 |
| 0.22002858 | -0.577520908 | 0.563587619 | 0.920706901 |
| 0.381681417 | 0.577516065 | 0.563590889 | 0.920706901 |
| 0.86489494 | 0.577463667 | 0.563626276 | 0.920706901 |
| 0.068357301 | 0.577451187 | 0.563634704 | 0.920706901 |
| 2.052992392 | 0.577377884 | 0.563684211 | 0.920706901 |
| 0.374256822 | 0.577318128 | 0.56372457 | 0.920706901 |
| 0.187203705 | 0.577279624 | 0.563750576 | 0.920706901 |
| 0.246753102 | -0.577267918 | 0.563758482 | 0.920706901 |
| 0.369177614 | 0.577261427 | 0.563762867 | 0.920706901 |
| 0.874317383 | -0.577253461 | 0.563768247 | 0.920706901 |
| 0.230505163 | -0.5772451 | 0.563773895 | 0.920706901 |
| 1.548219528 | 0.57716558 | 0.563827607 | 0.920757634 |
| 0.559291947 | -0.577128232 | 0.563852834 | 0.92076185 |
| 0.812703067 | 0.577052277 | 0.563904142 | 0.920793881 |
| 0.561380345 | -0.577026545 | 0.563921524 | 0.920793881 |
| 0.374276731 | -0.576957114 | 0.563968427 | 0.920793881 |
| 3.237233335 | -0.576927835 | 0.563988206 | 0.920793881 |
| 3.236036546 | 0.576886247 | 0.564016302 | 0.920793881 |
| 0.251452281 | -0.576875038 | 0.564023874 | 0.920793881 |
| 0.774112483 | -0.57686452 | 0.56403098 | 0.920793881 |
| 0.312444399 | 0.576710661 | 0.56413493 | 0.920926603 |
| 0.538836871 | -0.576640849 | 0.564182098 | 0.920966626 |
| 0.249357898 | 0.576555569 | 0.564239721 | 0.92102371 |
| 0.179953633 | 0.576521791 | 0.564262545 | 0.92102399 |
| 0.091479325 | 0.57635817 | 0.564373112 | 0.921133654 |
| 0.122097081 | 0.576355314 | 0.564375042 | 0.921133654 |
| 0.427956675 | 0.576156536 | 0.56450938 | 0.92119336 |
| 0.650449197 | -0.576128832 | 0.564528105 | 0.92119336 |
| 2.037759728 | -0.57612004 | 0.564534047 | 0.92119336 |
| 3.236080106 | -0.576114487 | 0.5645378 | 0.92119336 |
| 0.975740061 | 0.57606512 | 0.564571166 | 0.92119336 |
| 0.733671696 | -0.576044102 | 0.564585372 | 0.92119336 |
| 0.116915303 | 0.576029845 | 0.564595009 | 0.92119336 |
| 2.047671537 | -0.576010407 | 0.564608148 | 0.92119336 |
| 0.205461567 | 0.575999473 | 0.564615538 | 0.92119336 |
| 2.094391008 | -0.575903189 | 0.56468062 | 0.921262575 |
| 0.11567148 | -0.575828936 | 0.564730813 | 0.921307495 |
| 0.546285991 | 0.575648316 | 0.564852916 | 0.921395254 |
| 0.342515413 | -0.575589705 | 0.564892542 | 0.921395254 |
| 1.30849479 | -0.575549767 | 0.564919543 | 0.921395254 |
| 0.146725084 | -0.575538142 | 0.564927403 | 0.921395254 |
| 0.532330848 | 0.575532108 | 0.564931482 | 0.921395254 |
| 0.169835117 | -0.575458197 | 0.564981454 | 0.921395254 |

| | | | |
|---|---|---|---|
| 0.254820804 | 0.575440211 | 0.564993616 | 0.921395254 |
| 0.685614998 | -0.575438136 | 0.564995018 | 0.921395254 |
| 1.553039113 | 0.575428795 | 0.565001334 | 0.921395254 |
| 0.655987198 | 0.575380427 | 0.565034038 | 0.921395254 |
| 1.133648583 | 0.57535685 | 0.56504998 | 0.921395254 |
| 0.122563575 | 0.575269397 | 0.565109115 | 0.921395254 |
| 2.677807857 | -0.575203499 | 0.565153677 | 0.921395254 |
| 0.148664285 | -0.575153985 | 0.56518716 | 0.921395254 |
| 0.801295412 | -0.575082081 | 0.565235786 | 0.921395254 |
| 0.401070921 | -0.574995058 | 0.56529464 | 0.921395254 |
| 0.598316429 | -0.574984791 | 0.565301583 | 0.921395254 |
| 1.596864212 | -0.574971893 | 0.565310306 | 0.921395254 |
| 2.708738326 | -0.574935064 | 0.565335215 | 0.921395254 |
| 0.314929634 | 0.57493315 | 0.565336509 | 0.921395254 |
| 0.657785968 | 0.574904377 | 0.56535597 | 0.921395254 |
| 0.371452167 | -0.574856689 | 0.565388223 | 0.921395254 |
| 1.579731105 | 0.574844048 | 0.565396773 | 0.921395254 |
| 2.047532949 | -0.574799344 | 0.565427011 | 0.921395254 |
| 0.184653251 | -0.574790374 | 0.565433078 | 0.921395254 |
| 1.583240046 | -0.574771543 | 0.565445815 | 0.921395254 |
| 1.037355348 | 0.57466624 | 0.565517044 | 0.921395254 |
| 1.115959183 | -0.574628716 | 0.565542427 | 0.921395254 |
| 0.565495661 | -0.574612739 | 0.565553234 | 0.921395254 |
| 1.717606624 | 0.574589072 | 0.565569245 | 0.921395254 |
| 2.057343469 | -0.57452204 | 0.565614591 | 0.921395254 |
| 0.124382391 | -0.574490416 | 0.565635984 | 0.921395254 |
| 0.451586447 | 0.57447123 | 0.565648964 | 0.921395254 |
| 0.476414468 | -0.574452336 | 0.565661746 | 0.921395254 |
| 2.122952396 | 0.574401309 | 0.565696267 | 0.921395254 |
| 0.530610782 | 0.574392161 | 0.565702457 | 0.921395254 |
| 0.0673397 | -0.574389343 | 0.565704363 | 0.921395254 |
| 0.205319825 | -0.57438847 | 0.565704954 | 0.921395254 |
| 0.159918955 | -0.574349227 | 0.565731504 | 0.921395254 |
| 3.23664491 | -0.574342679 | 0.565735933 | 0.921395254 |
| 3.236860084 | 0.574331501 | 0.565743496 | 0.921395254 |
| 0.532276343 | -0.574297417 | 0.565766557 | 0.921395254 |
| 2.650324465 | -0.57428918 | 0.56577213 | 0.921395254 |
| 3.234245946 | 0.574253196 | 0.565796476 | 0.921395254 |
| 0.179747125 | -0.574241484 | 0.5658044 | 0.921395254 |
| 0.167279261 | 0.574132336 | 0.565878253 | 0.921444974 |
| 0.113065924 | -0.574129372 | 0.565880259 | 0.921444974 |
| 0.124985068 | -0.573987094 | 0.565976535 | 0.921547439 |
| 3.234885251 | 0.573969389 | 0.565988516 | 0.921547439 |
| 1.764918677 | 0.573879652 | 0.566049244 | 0.921593971 |
| 0.32071833 | -0.573860169 | 0.566062429 | 0.921593971 |

| | | | |
|---|---|---|---|
| 0.171888396 | -0.573785628 | 0.566112875 | 0.921639196 |
| 1.660837644 | 0.57371548 | 0.566160351 | 0.921679582 |
| 2.633732379 | 0.573658241 | 0.566199092 | 0.921705745 |
| 1.19176885 | -0.573598721 | 0.566239378 | 0.921732125 |
| 0.40351591 | 0.573567311 | 0.566260638 | 0.921732125 |
| 1.620307681 | -0.573485793 | 0.566315816 | 0.921785037 |
| 0.537613428 | 0.573409741 | 0.566367296 | 0.921791198 |
| 0.48848852 | 0.573377087 | 0.566389401 | 0.921791198 |
| 2.725841204 | -0.573365826 | 0.566397024 | 0.921791198 |
| 0.274717785 | -0.573278933 | 0.566455847 | 0.921791198 |
| 0.736033545 | -0.573235464 | 0.566485275 | 0.921791198 |
| 2.513025063 | -0.573229079 | 0.566489598 | 0.921791198 |
| 0.202250244 | -0.573216785 | 0.566497921 | 0.921791198 |
| 0.118341453 | -0.573212273 | 0.566500975 | 0.921791198 |
| 1.205037524 | 0.573168197 | 0.566530815 | 0.921802861 |
| 1.087582061 | -0.573038205 | 0.566618826 | 0.921863637 |
| 0.148391424 | -0.573020139 | 0.566631058 | 0.921863637 |
| 0.217920166 | 0.573000989 | 0.566644024 | 0.921863637 |
| 2.670099415 | 0.572942785 | 0.566683434 | 0.921863637 |
| 3.229856585 | -0.572912005 | 0.566704276 | 0.921863637 |
| 3.233964874 | 0.572861342 | 0.566738581 | 0.921863637 |
| 2.140616439 | -0.57285137 | 0.566745334 | 0.921863637 |
| 0.497802409 | 0.572845133 | 0.566749557 | 0.921863637 |
| 1.809031858 | 0.572747799 | 0.566815468 | 0.921933965 |
| 0.31932155 | -0.572667958 | 0.566869537 | 0.921983108 |
| 2.693515846 | -0.572636212 | 0.566891035 | 0.921983108 |
| 1.074303909 | 0.572601696 | 0.566914411 | 0.921984245 |
| 0.679717306 | -0.572562519 | 0.566940943 | 0.921990516 |
| 0.277870702 | -0.572519565 | 0.566970035 | 0.922000947 |
| 0.358737172 | 0.572428752 | 0.567031542 | 0.922064089 |
| 0.233341342 | 0.57227833 | 0.567133428 | 0.922115697 |
| 0.350246125 | 0.572270155 | 0.567138965 | 0.922115697 |
| 0.235532038 | -0.572264531 | 0.567142775 | 0.922115697 |
| 1.56396055 | 0.572247964 | 0.567153997 | 0.922115697 |
| 1.113763708 | 0.572151946 | 0.56721904 | 0.922148371 |
| 0.215157096 | 0.57204096 | 0.567294226 | 0.922148371 |
| 1.175378709 | -0.572001021 | 0.567321283 | 0.922148371 |
| 1.108517008 | 0.571990404 | 0.567328476 | 0.922148371 |
| 0.460409147 | -0.571990235 | 0.56732859 | 0.922148371 |
| 0.738687637 | -0.571974784 | 0.567339058 | 0.922148371 |
| 0.158161428 | -0.571973065 | 0.567340222 | 0.922148371 |
| 1.263302219 | 0.571950458 | 0.567355539 | 0.922148371 |
| 1.619721951 | -0.571885949 | 0.567399244 | 0.922153654 |
| 1.80937125 | 0.571811086 | 0.567449966 | 0.922153654 |
| 0.120202072 | -0.571808127 | 0.567451971 | 0.922153654 |

| | | | |
|---|---|---|---|
| 0.102264525 | -0.571705962 | 0.567521194 | 0.922153654 |
| 1.050403091 | 0.571704066 | 0.567522479 | 0.922153654 |
| 0.488222195 | 0.571683986 | 0.567536085 | 0.922153654 |
| 0.313157566 | 0.571675459 | 0.567541863 | 0.922153654 |
| 1.125582397 | 0.57159102 | 0.567599081 | 0.922153654 |
| 3.232996718 | 0.571577962 | 0.567607929 | 0.922153654 |
| 0.569089264 | -0.57150651 | 0.567656349 | 0.922153654 |
| 1.665812302 | 0.571499061 | 0.567661396 | 0.922153654 |
| 0.168413228 | -0.571497129 | 0.567662706 | 0.922153654 |
| 3.234374467 | -0.571494576 | 0.567664436 | 0.922153654 |
| 0.766880983 | 0.571318463 | 0.567783789 | 0.922153654 |
| 0.547658375 | -0.57126698 | 0.567818681 | 0.922153654 |
| 0.246192974 | 0.57123531 | 0.567840146 | 0.922153654 |
| 0.176423053 | 0.57116842 | 0.567885483 | 0.922153654 |
| 0.365280429 | 0.571109642 | 0.567925323 | 0.922153654 |
| 1.631514339 | 0.571107337 | 0.567926885 | 0.922153654 |
| 1.631514339 | 0.571107337 | 0.567926885 | 0.922153654 |
| 1.04321593 | -0.571090894 | 0.567938031 | 0.922153654 |
| 0.628824248 | 0.571072698 | 0.567950365 | 0.922153654 |
| 0.483318218 | 0.571071533 | 0.567951155 | 0.922153654 |
| 0.468476897 | -0.571058486 | 0.567959998 | 0.922153654 |
| 0.215811584 | -0.571034646 | 0.567976158 | 0.922153654 |
| 0.18857677 | -0.571019427 | 0.567986474 | 0.922153654 |
| 0.290163378 | 0.571012752 | 0.567990998 | 0.922153654 |
| 0.369143823 | -0.57098058 | 0.568012807 | 0.922153654 |
| 0.263669482 | -0.570975087 | 0.568016531 | 0.922153654 |
| 2.010079353 | 0.570916572 | 0.568056197 | 0.922160466 |
| 0.215221182 | 0.57090198 | 0.568066089 | 0.922160466 |
| 0.165207922 | -0.570835736 | 0.568110997 | 0.922196546 |
| 2.627082802 | -0.570767414 | 0.568157314 | 0.922234912 |
| 2.623463353 | 0.570657145 | 0.568232074 | 0.922319441 |
| 0.464931588 | -0.570559429 | 0.568298327 | 0.922390154 |
| 0.127556838 | -0.570494558 | 0.568342312 | 0.922400676 |
| 0.261776117 | -0.57048295 | 0.568350183 | 0.922400676 |
| 2.109422331 | 0.570426028 | 0.56838878 | 0.922426497 |
| 2.652843112 | 0.570324821 | 0.568457409 | 0.922478736 |
| 0.716266349 | 0.570276622 | 0.568490095 | 0.922478736 |
| 0.134243834 | -0.570264042 | 0.568498626 | 0.922478736 |
| 0.832388681 | -0.570244726 | 0.568511725 | 0.922478736 |
| 0.547416462 | 0.57020014 | 0.568541961 | 0.922490983 |
| 1.084043775 | -0.570115432 | 0.568599409 | 0.92254738 |
| 1.017274516 | -0.570024023 | 0.568661404 | 0.922561513 |
| 0.526736515 | -0.5699774 | 0.568693027 | 0.922561513 |
| 0.083465086 | 0.569952791 | 0.568709718 | 0.922561513 |
| 3.239631667 | 0.569909459 | 0.568739109 | 0.922561513 |

| | | | |
|---|---|---|---|
| 0.193343723 | 0.569907598 | 0.568740371 | 0.922561513 |
| 0.631372113 | 0.569843431 | 0.568783895 | 0.922561513 |
| 0.146631544 | 0.569835422 | 0.568789328 | 0.922561513 |
| 0.512874221 | 0.569808056 | 0.568807891 | 0.922561513 |
| 1.691558697 | 0.569801501 | 0.568812337 | 0.922561513 |
| 2.014387902 | 0.569745819 | 0.568850108 | 0.92258316 |
| 0.517433962 | 0.569695247 | 0.568884414 | 0.92258316 |
| 0.325622295 | 0.569681474 | 0.568893758 | 0.92258316 |
| 0.604409007 | -0.569455864 | 0.569046815 | 0.922794567 |
| 0.53757495 | -0.569402087 | 0.569083301 | 0.922816929 |
| 0.21594914 | -0.569299356 | 0.569153004 | 0.922870697 |
| 0.501252292 | -0.569278235 | 0.569167335 | 0.922870697 |
| 3.233278495 | -0.569233181 | 0.569197906 | 0.922870697 |
| 2.641317267 | -0.569215493 | 0.569209908 | 0.922870697 |
| 0.115820475 | 0.569153708 | 0.569251833 | 0.922870697 |
| 0.31877191 | 0.569128054 | 0.569269241 | 0.922870697 |
| 0.35343107 | -0.569119056 | 0.569275347 | 0.922870697 |
| 1.5224931 | 0.569017647 | 0.569344164 | 0.922930873 |
| 0.505194479 | -0.568927365 | 0.569405434 | 0.922930873 |
| 0.580633422 | -0.568900322 | 0.569423787 | 0.922930873 |
| 0.355174969 | -0.568841101 | 0.569463979 | 0.922930873 |
| 0.213267242 | 0.568808833 | 0.56948588 | 0.922930873 |
| 1.523046172 | 0.568782902 | 0.56950348 | 0.922930873 |
| 0.303271341 | -0.568711035 | 0.569552258 | 0.922930873 |
| 0.100795375 | 0.568688188 | 0.569567765 | 0.922930873 |
| 0.26351687 | 0.568600959 | 0.569626974 | 0.922930873 |
| 0.526534401 | -0.56859493 | 0.569631066 | 0.922930873 |
| 2.143369511 | 0.56859112 | 0.569633652 | 0.922930873 |
| 2.042070214 | 0.568557048 | 0.569656781 | 0.922930873 |
| 2.079820412 | 0.568554344 | 0.569658616 | 0.922930873 |
| 1.148446322 | 0.568550286 | 0.569661371 | 0.922930873 |
| 1.635228439 | -0.56852727 | 0.569676994 | 0.922930873 |
| 0.525407274 | 0.568470575 | 0.56971548 | 0.922930873 |
| 1.079953491 | 0.56843858 | 0.5697372 | 0.922930873 |
| 0.673937623 | -0.568385135 | 0.569773482 | 0.922930873 |
| 1.074125328 | -0.568337003 | 0.569806157 | 0.922930873 |
| 0.512951634 | 0.56831228 | 0.569822942 | 0.922930873 |
| 0.375627221 | 0.568296283 | 0.569833802 | 0.922930873 |
| 0.366980355 | 0.568255011 | 0.569861823 | 0.922930873 |
| 3.238204863 | 0.568179704 | 0.569912951 | 0.922930873 |
| 0.307569591 | -0.56816603 | 0.569922236 | 0.922930873 |
| 0.260242126 | -0.568161492 | 0.569925317 | 0.922930873 |
| 0.61125442 | 0.56806525 | 0.569990662 | 0.922930873 |
| 1.214556402 | 0.568057677 | 0.569995805 | 0.922930873 |
| 1.025252208 | 0.56801689 | 0.570023499 | 0.922930873 |

| | | | |
|---|---|---|---|
| 0.149846586 | 0.567998108 | 0.570036252 | 0.922930873 |
| 1.620658897 | 0.567935959 | 0.570078454 | 0.922930873 |
| 0.115122806 | 0.567931579 | 0.570081428 | 0.922930873 |
| 0.34073812 | -0.567918842 | 0.570090077 | 0.922930873 |
| 0.105993583 | 0.567906563 | 0.570098416 | 0.922930873 |
| 1.574583115 | 0.567890116 | 0.570109584 | 0.922930873 |
| 1.088036343 | -0.567884446 | 0.570113434 | 0.922930873 |
| 2.048987636 | -0.567824593 | 0.570154079 | 0.922930873 |
| 3.239465259 | 0.567808838 | 0.570164778 | 0.922930873 |
| 0.177351266 | -0.567793695 | 0.570175062 | 0.922930873 |
| 0.107264738 | -0.5676914 | 0.570244532 | 0.923006577 |
| 0.098329113 | -0.567615134 | 0.570296329 | 0.923053667 |
| 0.27118372 | -0.567484839 | 0.570384824 | 0.923158062 |
| 0.935608045 | -0.567453312 | 0.570406238 | 0.923158062 |
| 1.142470916 | 0.567228258 | 0.570559112 | 0.923353916 |
| 3.245908231 | -0.56717996 | 0.570591922 | 0.923353916 |
| 1.092900281 | -0.567158098 | 0.570606774 | 0.923353916 |
| 0.491049383 | -0.567110693 | 0.570638979 | 0.923353916 |
| 0.117518667 | -0.567080252 | 0.570659659 | 0.923353916 |
| 0.42923049 | -0.567071192 | 0.570665815 | 0.923353916 |
| 0.426344868 | -0.566946072 | 0.570750821 | 0.923353916 |
| 1.102427985 | -0.566945053 | 0.570751514 | 0.923353916 |
| 0.144929479 | 0.566881705 | 0.570794555 | 0.923353916 |
| 0.736257173 | 0.566877207 | 0.570797611 | 0.923353916 |
| 0.340042931 | 0.566857364 | 0.570811093 | 0.923353916 |
| 0.251572907 | -0.566834977 | 0.570826305 | 0.923353916 |
| 2.608615501 | -0.566829132 | 0.570830276 | 0.923353916 |
| 0.577301325 | 0.566807172 | 0.570845197 | 0.923353916 |
| 2.825121891 | -0.566701058 | 0.570917302 | 0.923361767 |
| 0.698830956 | -0.566666485 | 0.570940795 | 0.923361767 |
| 1.061847152 | 0.566630178 | 0.570965468 | 0.923361767 |
| 2.247993099 | 0.566613308 | 0.570976932 | 0.923361767 |
| 1.52866705 | -0.566598859 | 0.57098675 | 0.923361767 |
| 3.244325672 | -0.566582334 | 0.57099798 | 0.923361767 |
| 2.741928153 | 0.566541032 | 0.571026048 | 0.923361767 |
| 2.09272626 | 0.566532664 | 0.571031734 | 0.923361767 |
| 0.162334868 | -0.56636092 | 0.571148455 | 0.923440604 |
| 0.304293005 | -0.56633959 | 0.571162953 | 0.923440604 |
| 0.192427377 | -0.566329593 | 0.571169747 | 0.923440604 |
| 3.237629046 | -0.566327251 | 0.571171339 | 0.923440604 |
| 0.096360111 | 0.566290968 | 0.571195999 | 0.923443753 |
| 0.379772123 | -0.566222628 | 0.57124245 | 0.923446355 |
| 0.123012307 | -0.566189289 | 0.571265111 | 0.923446355 |
| 0.277822031 | 0.566188327 | 0.571265764 | 0.923446355 |
| 0.52246186 | -0.566072992 | 0.571344162 | 0.923446355 |

| | | | |
|---|---|---|---|
| 1.623219329 | -0.566065503 | 0.571349253 | 0.923446355 |
| 0.436139624 | -0.566038664 | 0.571367497 | 0.923446355 |
| 2.639030702 | -0.566014177 | 0.571384143 | 0.923446355 |
| 0.534714577 | -0.565984062 | 0.571404615 | 0.923446355 |
| 0.323186027 | 0.56596537 | 0.571417322 | 0.923446355 |
| 0.146714635 | 0.565926767 | 0.571443565 | 0.923446355 |
| 3.240562607 | 0.565904021 | 0.571459028 | 0.923446355 |
| 0.251440257 | -0.565887647 | 0.571470159 | 0.923446355 |
| 0.331877156 | 0.565808928 | 0.571523677 | 0.92347769 |
| 0.506887442 | 0.565759432 | 0.571557328 | 0.92347769 |
| 0.483068241 | 0.565758898 | 0.571557691 | 0.92347769 |
| 0.603084576 | -0.565589366 | 0.571672959 | 0.923624092 |
| 1.058460252 | -0.565508088 | 0.571728225 | 0.923624092 |
| 2.658662445 | -0.565476445 | 0.571749741 | 0.923624092 |
| 0.132635095 | -0.565468373 | 0.57175523 | 0.923624092 |
| 2.059293446 | -0.565458585 | 0.571761886 | 0.923624092 |
| 0.495217055 | -0.565320712 | 0.571855644 | 0.923699655 |
| 0.396150306 | -0.565307628 | 0.571864541 | 0.923699655 |
| 0.594885081 | 0.565289574 | 0.571876819 | 0.923699655 |
| 0.228988289 | 0.56523411 | 0.571914539 | 0.923723883 |
| 0.629370482 | 0.565195807 | 0.571940588 | 0.923729262 |
| 3.233057777 | -0.56511429 | 0.571996029 | 0.923734264 |
| 0.189013555 | -0.565018752 | 0.572061009 | 0.923734264 |
| 0.423946515 | 0.564992952 | 0.572078558 | 0.923734264 |
| 0.175168793 | -0.564973614 | 0.572091712 | 0.923734264 |
| 0.825966473 | 0.564968399 | 0.572095258 | 0.923734264 |
| 2.073391895 | 0.564961139 | 0.572100197 | 0.923734264 |
| 0.78775006 | -0.564930353 | 0.572121138 | 0.923734264 |
| 0.550792393 | -0.564924024 | 0.572125442 | 0.923734264 |
| 2.033007631 | -0.564823572 | 0.572193772 | 0.923807902 |
| 0.27248311 | -0.564731918 | 0.572256121 | 0.923838315 |
| 0.445976869 | -0.564721206 | 0.572263408 | 0.923838315 |
| 0.467437602 | -0.564670876 | 0.572297647 | 0.923838315 |
| 0.534693438 | 0.564652297 | 0.572310287 | 0.923838315 |
| 1.203966075 | -0.564628876 | 0.57232622 | 0.923838315 |
| 0.110134057 | 0.564567469 | 0.572367997 | 0.923844561 |
| 0.21466661 | 0.56455639 | 0.572375535 | 0.923844561 |
| 0.300929209 | 0.564514396 | 0.572404106 | 0.923853933 |
| 0.644578125 | 0.56448106 | 0.572426786 | 0.923853933 |
| 0.172672487 | -0.564285002 | 0.572560186 | 0.923988354 |
| 3.235672719 | 0.564283991 | 0.572560875 | 0.923988354 |
| 0.346404711 | 0.564224564 | 0.572601312 | 0.923988354 |
| 0.346404711 | 0.564224564 | 0.572601312 | 0.923988354 |
| 0.408994391 | -0.564191659 | 0.572623704 | 0.923988354 |
| 1.112090954 | -0.564044856 | 0.572723606 | 0.924059114 |

| | | | |
|---|---|---|---|
| 2.10838439 | 0.564021992 | 0.572739166 | 0.924059114 |
| 1.155601632 | 0.56389453 | 0.572825913 | 0.924059114 |
| 0.510257001 | -0.563884191 | 0.57283295 | 0.924059114 |
| 0.141555457 | 0.563839469 | 0.572863388 | 0.924059114 |
| 0.403887583 | 0.563660764 | 0.572985024 | 0.924059114 |
| 0.23720703 | -0.563616512 | 0.573015147 | 0.924059114 |
| 0.569599177 | 0.563613366 | 0.573017289 | 0.924059114 |
| 0.234678169 | -0.563585901 | 0.573035984 | 0.924059114 |
| 1.554188557 | 0.563529875 | 0.573074123 | 0.924059114 |
| 0.23421061 | -0.563527424 | 0.573075791 | 0.924059114 |
| 0.51692376 | 0.563522886 | 0.57307888 | 0.924059114 |
| 0.411611042 | -0.563518574 | 0.573081816 | 0.924059114 |
| 0.528104543 | -0.563402772 | 0.57316065 | 0.924059114 |
| 0.516089848 | 0.563283611 | 0.573241776 | 0.924059114 |
| 0.516089848 | 0.563283611 | 0.573241776 | 0.924059114 |
| 0.516089848 | 0.563283611 | 0.573241776 | 0.924059114 |
| 0.442755655 | 0.563267739 | 0.573252582 | 0.924059114 |
| 0.125906124 | 0.563262005 | 0.573256487 | 0.924059114 |
| 0.585368194 | 0.56322878 | 0.573279108 | 0.924059114 |
| 1.636544551 | 0.5632229 | 0.573283111 | 0.924059114 |
| 0.115185227 | -0.563195016 | 0.573302096 | 0.924059114 |
| 0.19445825 | 0.563173624 | 0.573316661 | 0.924059114 |
| 0.195416174 | -0.56314931 | 0.573333217 | 0.924059114 |
| 2.123262198 | 0.5631294 | 0.573346773 | 0.924059114 |
| 0.89190942 | 0.563123384 | 0.573350869 | 0.924059114 |
| 0.527775064 | 0.563109456 | 0.573360353 | 0.924059114 |
| 0.250761049 | 0.563058433 | 0.573395095 | 0.924059114 |
| 0.175742999 | -0.563040862 | 0.573407059 | 0.924059114 |
| 0.716007966 | 0.563001533 | 0.57343384 | 0.924059114 |
| 0.704667603 | -0.562999056 | 0.573435526 | 0.924059114 |
| 0.134481066 | -0.562966186 | 0.57345791 | 0.924059114 |
| 0.646080745 | -0.56296444 | 0.573459099 | 0.924059114 |
| 0.492262394 | 0.562931472 | 0.573481548 | 0.924059114 |
| 3.234761871 | 0.562821876 | 0.573556183 | 0.924059114 |
| 0.546893879 | -0.562640633 | 0.573679617 | 0.924059114 |
| 0.570183104 | 0.562609857 | 0.573700579 | 0.924059114 |
| 0.317155639 | -0.56260772 | 0.573702034 | 0.924059114 |
| 2.654165177 | 0.562604976 | 0.573703903 | 0.924059114 |
| 2.042906482 | -0.562584894 | 0.573717581 | 0.924059114 |
| 0.203849136 | 0.562549931 | 0.573741394 | 0.924059114 |
| 0.12544395 | -0.562539358 | 0.573748596 | 0.924059114 |
| 0.149714576 | -0.562527676 | 0.573756553 | 0.924059114 |
| 0.215525577 | -0.562512075 | 0.573767179 | 0.924059114 |
| 2.033250406 | -0.56248154 | 0.573787977 | 0.924059114 |
| 0.452013324 | -0.562463685 | 0.573800139 | 0.924059114 |

| | | | |
| --- | --- | --- | --- |
| 0.654427449 | -0.562443201 | 0.573814092 | 0.924059114 |
| 2.666166665 | -0.562427903 | 0.573824512 | 0.924059114 |
| 0.163733431 | 0.562343767 | 0.573881824 | 0.924059114 |
| 0.237575158 | 0.56231517 | 0.573901305 | 0.924059114 |
| 0.350597964 | -0.562283287 | 0.573923024 | 0.924059114 |
| 1.100344531 | 0.562264104 | 0.573936091 | 0.924059114 |
| 2.11926745 | 0.562259931 | 0.573938934 | 0.924059114 |
| 0.173805232 | -0.562206204 | 0.573975535 | 0.924059114 |
| 0.335844528 | -0.562195096 | 0.573983102 | 0.924059114 |
| 1.559979066 | 0.562130615 | 0.574027031 | 0.924059114 |
| 0.275768092 | -0.562015037 | 0.574105774 | 0.924059114 |
| 0.197658113 | 0.561980966 | 0.574128988 | 0.924059114 |
| 0.335493021 | 0.561971871 | 0.574135185 | 0.924059114 |
| 0.36235308 | -0.561937468 | 0.574158625 | 0.924059114 |
| 0.735262325 | -0.561918022 | 0.574171875 | 0.924059114 |
| 0.650788933 | -0.561916839 | 0.57417268 | 0.924059114 |
| 0.471450089 | -0.561904888 | 0.574180823 | 0.924059114 |
| 1.650338854 | 0.561884993 | 0.574194379 | 0.924059114 |
| 2.690445454 | 0.561868845 | 0.574205382 | 0.924059114 |
| 0.409293484 | -0.561867989 | 0.574205965 | 0.924059114 |
| 0.604554041 | -0.561865012 | 0.574207994 | 0.924059114 |
| 0.31024088 | -0.561750111 | 0.574286287 | 0.924059114 |
| 0.368313326 | 0.561748609 | 0.574287311 | 0.924059114 |
| 0.456560515 | -0.56166764 | 0.574342486 | 0.924059114 |
| 1.101017788 | 0.561652917 | 0.574352519 | 0.924059114 |
| 0.23312002 | 0.561648426 | 0.574355579 | 0.924059114 |
| 0.716756367 | -0.56164311 | 0.574359202 | 0.924059114 |
| 0.073052762 | -0.561634029 | 0.57436539 | 0.924059114 |
| 0.918269106 | 0.561580121 | 0.574402128 | 0.924059114 |
| 0.246432165 | -0.561572769 | 0.574407138 | 0.924059114 |
| 2.027482307 | -0.561557444 | 0.574417582 | 0.924059114 |
| 2.081557065 | -0.561454493 | 0.574487744 | 0.924135419 |
| 1.523285307 | 0.561388469 | 0.574532743 | 0.924140388 |
| 1.091611232 | 0.561356405 | 0.574554597 | 0.924140388 |
| 2.632618159 | -0.561301734 | 0.57459186 | 0.924140388 |
| 2.045550222 | -0.561250141 | 0.574627026 | 0.924140388 |
| 0.286483388 | -0.561211112 | 0.574653629 | 0.924140388 |
| 0.286483388 | -0.561211112 | 0.574653629 | 0.924140388 |
| 3.239295592 | 0.561190641 | 0.574667582 | 0.924140388 |
| 0.251927545 | 0.561183177 | 0.57467267 | 0.924140388 |
| 2.061515534 | 0.561063845 | 0.574754014 | 0.924216274 |
| 1.543112247 | 0.561032219 | 0.574775573 | 0.924216274 |
| 0.302151245 | 0.561013759 | 0.574788158 | 0.924216274 |
| 0.389091226 | 0.560980566 | 0.574810786 | 0.924216274 |
| 0.767665482 | 0.56089558 | 0.574868723 | 0.924272879 |

| | | | |
|---|---|---|---|
| 0.604187131 | 0.560828546 | 0.574914424 | 0.924292656 |
| 1.259908099 | 0.56077623 | 0.574950093 | 0.924292656 |
| 0.351841849 | -0.560730731 | 0.574981115 | 0.924292656 |
| 0.498241464 | -0.560712322 | 0.574993666 | 0.924292656 |
| 1.187577763 | 0.560710818 | 0.574994691 | 0.924292656 |
| 3.236798043 | 0.560596879 | 0.57507238 | 0.924350515 |
| 1.027116932 | -0.560575877 | 0.5750867 | 0.924350515 |
| 2.626448512 | 0.560552618 | 0.57510256 | 0.924350515 |
| 0.123305107 | 0.56049837 | 0.575139551 | 0.924350515 |
| 0.668749038 | -0.56049132 | 0.575144359 | 0.924350515 |
| 0.360619773 | -0.56044279 | 0.575177452 | 0.924353834 |
| 0.741007782 | 0.560421613 | 0.575191893 | 0.924353834 |
| 0.287804277 | -0.560357448 | 0.57523565 | 0.92435885 |
| 0.341634321 | 0.560300093 | 0.575274764 | 0.92435885 |
| 0.177422297 | 0.560293854 | 0.575279019 | 0.92435885 |
| 0.598761191 | 0.560283684 | 0.575285955 | 0.92435885 |
| 1.183571623 | -0.560244193 | 0.575312887 | 0.924365595 |
| 0.258410732 | -0.560128969 | 0.575391472 | 0.924417834 |
| 0.218847662 | 0.560121233 | 0.575396749 | 0.924417834 |
| 3.236213708 | 0.560079732 | 0.575425054 | 0.924417834 |
| 1.63910254 | -0.559903413 | 0.575545321 | 0.924417834 |
| 0.29583216 | 0.559846742 | 0.575583978 | 0.924417834 |
| 0.295784791 | 0.5597444 | 0.575653793 | 0.924417834 |
| 0.132648177 | 0.559738648 | 0.575657717 | 0.924417834 |
| 1.013773943 | 0.559715244 | 0.575673683 | 0.924417834 |
| 2.643399397 | -0.559684826 | 0.575694434 | 0.924417834 |
| 0.738013234 | 0.559640423 | 0.575724727 | 0.924417834 |
| 0.131437054 | -0.559607481 | 0.575747201 | 0.924417834 |
| 2.632584835 | 0.559556565 | 0.575781938 | 0.924417834 |
| 0.887053322 | -0.559544161 | 0.575790401 | 0.924417834 |
| 0.513007173 | -0.559539942 | 0.57579328 | 0.924417834 |
| 0.557539377 | 0.559535445 | 0.575796348 | 0.924417834 |
| 0.18102172 | -0.559534185 | 0.575797208 | 0.924417834 |
| 0.192375797 | 0.559483214 | 0.575831984 | 0.924417834 |
| 0.319425686 | -0.559472447 | 0.57583933 | 0.924417834 |
| 3.240205771 | -0.559469068 | 0.575841636 | 0.924417834 |
| 2.684133946 | -0.559445714 | 0.57585757 | 0.924417834 |
| 1.561805061 | -0.559412381 | 0.575880314 | 0.924417834 |
| 0.1827811 | 0.559409149 | 0.575882519 | 0.924417834 |
| 2.117677629 | -0.559250627 | 0.575990686 | 0.924417834 |
| 3.23543933 | -0.559223023 | 0.576009522 | 0.924417834 |
| 1.541595412 | -0.559207064 | 0.576020413 | 0.924417834 |
| 0.607520916 | 0.559193143 | 0.576029912 | 0.924417834 |
| 0.365955986 | 0.559187288 | 0.576033908 | 0.924417834 |
| 1.590389853 | -0.559174943 | 0.576042332 | 0.924417834 |

| | | | |
| --- | --- | --- | --- |
| 0.54316522 | -0.559153434 | 0.57605701 | 0.924417834 |
| 0.613947407 | -0.559051582 | 0.576126518 | 0.924417834 |
| 2.677332701 | -0.558978797 | 0.576176191 | 0.924417834 |
| 0.755519095 | 0.558904289 | 0.576227042 | 0.924417834 |
| 1.247545706 | 0.558890592 | 0.576236391 | 0.924417834 |
| 1.625271433 | -0.558835669 | 0.576273877 | 0.924417834 |
| 0.542846968 | -0.55882886 | 0.576278524 | 0.924417834 |
| 0.395595257 | 0.558825931 | 0.576280523 | 0.924417834 |
| 0.192898694 | -0.558801452 | 0.576297231 | 0.924417834 |
| 0.396771986 | -0.558795828 | 0.57630107 | 0.924417834 |
| 1.639652009 | 0.558785902 | 0.576307845 | 0.924417834 |
| 2.617806782 | -0.558679151 | 0.576380711 | 0.924417834 |
| 2.117492709 | -0.558678512 | 0.576381147 | 0.924417834 |
| 0.337746173 | -0.558611531 | 0.576426869 | 0.924417834 |
| 1.565296051 | -0.558609715 | 0.576428109 | 0.924417834 |
| 2.113722313 | -0.558566184 | 0.576457824 | 0.924417834 |
| 0.283952451 | -0.558535046 | 0.57647908 | 0.924417834 |
| 2.755834319 | -0.558523375 | 0.576487048 | 0.924417834 |
| 2.755834319 | -0.558523375 | 0.576487048 | 0.924417834 |
| 2.755834319 | -0.558523375 | 0.576487048 | 0.924417834 |
| 0.275575706 | -0.558478061 | 0.576517982 | 0.924417834 |
| 1.533836181 | -0.558472412 | 0.576521838 | 0.924417834 |
| 3.23524493 | -0.55844057 | 0.576543576 | 0.924417834 |
| 1.665393025 | -0.558407947 | 0.576565847 | 0.924417834 |
| 0.220608268 | 0.558401537 | 0.576570223 | 0.924417834 |
| 0.369442902 | -0.558397225 | 0.576573167 | 0.924417834 |
| 1.642576386 | -0.558316287 | 0.576628425 | 0.924448222 |
| 0.452160486 | 0.558302855 | 0.576637596 | 0.924448222 |
| 0.24492055 | 0.558227048 | 0.576689353 | 0.92448972 |
| 0.375811214 | -0.558178055 | 0.576722805 | 0.92448972 |
| 2.621250258 | -0.558165034 | 0.576731695 | 0.92448972 |
| 1.133106139 | 0.558107318 | 0.576771104 | 0.924512434 |
| 0.223706547 | -0.558069554 | 0.57679689 | 0.924512434 |
| 0.071987635 | 0.558015214 | 0.576833995 | 0.924512434 |
| 0.314143834 | -0.558011078 | 0.57683682 | 0.924512434 |
| 0.331973566 | 0.557955676 | 0.576874651 | 0.924536622 |
| 0.098525731 | -0.557915703 | 0.576901948 | 0.924540152 |
| 1.547824236 | -0.557877137 | 0.576928285 | 0.924540152 |
| 0.418998454 | 0.557851217 | 0.576945986 | 0.924540152 |
| 0.588791014 | 0.557779057 | 0.576995266 | 0.924540152 |
| 1.62894787 | 0.557772017 | 0.577000073 | 0.924540152 |
| 0.32627284 | -0.557743803 | 0.577019342 | 0.924540152 |
| 0.263797361 | 0.557650832 | 0.577082838 | 0.924540152 |
| 0.232600349 | -0.557533569 | 0.57716293 | 0.924540152 |
| 0.330866989 | 0.557532025 | 0.577163985 | 0.924540152 |

| | | | |
|---|---|---|---|
| 1.099762708 | -0.557526363 | 0.577167852 | 0.924540152 |
| 1.511658582 | -0.557517357 | 0.577174003 | 0.924540152 |
| 0.258096792 | -0.557504437 | 0.577182829 | 0.924540152 |
| 1.545851775 | -0.557476071 | 0.577202204 | 0.924540152 |
| 2.708256844 | 0.557414779 | 0.57724407 | 0.924540152 |
| 0.732781561 | 0.557410657 | 0.577246886 | 0.924540152 |
| 0.69289176 | -0.557394466 | 0.577257945 | 0.924540152 |
| 1.570875912 | 0.557386446 | 0.577263424 | 0.924540152 |
| 2.092946298 | -0.557299851 | 0.577322577 | 0.92459847 |
| 0.583534411 | -0.55725056 | 0.57735625 | 0.924615976 |
| 0.301005445 | -0.557131858 | 0.577437343 | 0.92468569 |
| 1.647630047 | -0.557120258 | 0.577445267 | 0.92468569 |
| 0.172773885 | 0.557086564 | 0.577468287 | 0.924686133 |
| 1.129175916 | 0.557019411 | 0.577514167 | 0.924717665 |
| 0.481961874 | -0.556988993 | 0.577534949 | 0.924717665 |
| 3.241822695 | -0.556957876 | 0.57755621 | 0.924717665 |
| 0.274546437 | -0.556916692 | 0.57758435 | 0.924722025 |
| 2.072509878 | -0.556858151 | 0.57762435 | 0.924722025 |
| 3.236123775 | 0.55685403 | 0.577627165 | 0.924722025 |
| 2.635290699 | 0.556787474 | 0.577672643 | 0.924728825 |
| 1.586394901 | -0.556781243 | 0.577676901 | 0.924728825 |
| 2.102435858 | -0.556727434 | 0.57771367 | 0.924736711 |
| 0.144595606 | 0.556691003 | 0.577738565 | 0.924736711 |
| 1.607295283 | -0.556674182 | 0.57775006 | 0.924736711 |
| 0.543546137 | -0.556635729 | 0.577776337 | 0.924742366 |
| 1.999213683 | -0.556528969 | 0.577849296 | 0.924822732 |
| 0.488982672 | -0.556421691 | 0.577922614 | 0.924867788 |
| 2.68174779 | 0.556421209 | 0.577922943 | 0.924867788 |
| 3.23685403 | 0.55629679 | 0.578007981 | 0.92496747 |
| 1.569683473 | 0.556238327 | 0.578047941 | 0.924995009 |
| 1.163631664 | 0.556152102 | 0.57810688 | 0.925052915 |
| 2.695889607 | -0.555865013 | 0.578303137 | 0.925330537 |
| 0.550429304 | -0.555717107 | 0.57840426 | 0.925455921 |
| 2.670190229 | -0.555639114 | 0.578457587 | 0.925504823 |
| 0.066656901 | -0.555518665 | 0.578539947 | 0.925581818 |
| 0.267836201 | -0.555398891 | 0.578621851 | 0.925581818 |
| 1.097451568 | -0.555394753 | 0.57862468 | 0.925581818 |
| 1.667135167 | -0.555336356 | 0.578664616 | 0.925581818 |
| 0.169191693 | -0.555334638 | 0.578665791 | 0.925581818 |
| 0.616563875 | -0.555331268 | 0.578668095 | 0.925581818 |
| 2.051953852 | -0.55530901 | 0.578683317 | 0.925581818 |
| 0.20162833 | -0.55530241 | 0.578687831 | 0.925581818 |
| 0.121391041 | 0.555226347 | 0.57873985 | 0.925600609 |
| 0.137893941 | 0.555201143 | 0.578757087 | 0.925600609 |
| 3.230239559 | -0.555185368 | 0.578767876 | 0.925600609 |

| | | | |
|---|---|---|---|
| 3.232841715 | 0.555151539 | 0.578791013 | 0.925601203 |
| 0.155598551 | -0.555104118 | 0.578823447 | 0.925616664 |
| 0.817007331 | -0.555013391 | 0.578885501 | 0.925679489 |
| 1.064635628 | -0.554932117 | 0.578941093 | 0.925697038 |
| 0.330034849 | -0.554891711 | 0.578968732 | 0.925697038 |
| 0.341661629 | 0.554835957 | 0.57900687 | 0.925697038 |
| 0.618300368 | -0.554834443 | 0.579007906 | 0.925697038 |
| 0.624013638 | -0.5548126 | 0.579022848 | 0.925697038 |
| 0.310336695 | -0.554797638 | 0.579033083 | 0.925697038 |
| 0.74251936 | -0.554758492 | 0.579059862 | 0.92570345 |
| 2.144032471 | -0.554654445 | 0.579131041 | 0.925756458 |
| 0.255560252 | 0.554643457 | 0.579138559 | 0.925756458 |
| 3.245530973 | -0.554575608 | 0.579184977 | 0.925770397 |
| 0.457772425 | -0.554511228 | 0.579229023 | 0.925770397 |
| 0.626300984 | -0.554502431 | 0.579235043 | 0.925770397 |
| 1.047030391 | -0.554443031 | 0.579275683 | 0.925770397 |
| 2.619128502 | -0.55443819 | 0.579278996 | 0.925770397 |
| 0.330896569 | 0.554405835 | 0.579301134 | 0.925770397 |
| 3.2316649 | 0.554397749 | 0.579306666 | 0.925770397 |
| 3.236343157 | -0.554354751 | 0.579336087 | 0.925781025 |
| 1.096675834 | -0.554185735 | 0.57945174 | 0.925929447 |
| 0.475852046 | 0.554121788 | 0.5794955 | 0.925939411 |
| 0.266447904 | -0.554110063 | 0.579503524 | 0.925939411 |
| 0.545425109 | -0.554032607 | 0.579556531 | 0.925987717 |
| 3.240343068 | -0.553997665 | 0.579580444 | 0.925989535 |
| 1.027409371 | 0.553927183 | 0.579628681 | 0.926030214 |
| 0.503075657 | -0.553815399 | 0.579705189 | 0.926089004 |
| 1.145960972 | -0.553796091 | 0.579718404 | 0.926089004 |
| 1.170923233 | -0.553773579 | 0.579733812 | 0.926089004 |
| 0.114013009 | -0.553726188 | 0.57976625 | 0.926104435 |
| 0.836557961 | -0.553618959 | 0.579839648 | 0.926185292 |
| 1.07705552 | 0.553497612 | 0.579922716 | 0.92622981 |
| 0.071104112 | 0.553443784 | 0.579959565 | 0.92622981 |
| 0.503986427 | -0.553429503 | 0.579969341 | 0.92622981 |
| 3.238622279 | 0.553410767 | 0.579982168 | 0.92622981 |
| 0.391265922 | 0.55336143 | 0.580015944 | 0.92622981 |
| 2.095493069 | 0.553355502 | 0.580020003 | 0.92622981 |
| 1.638393799 | 0.553331191 | 0.580036647 | 0.92622981 |
| 0.273504321 | -0.553312027 | 0.580049767 | 0.92622981 |
| 1.656191987 | -0.553196281 | 0.580129014 | 0.926312004 |
| 0.102661032 | 0.553170293 | 0.580146807 | 0.926312004 |
| 1.632147121 | 0.55312128 | 0.580180366 | 0.926329209 |
| 0.253687591 | -0.553041073 | 0.580235286 | 0.926351194 |
| 0.4608237 | 0.553034622 | 0.580239703 | 0.926351194 |
| 1.156776975 | 0.552955755 | 0.580293707 | 0.926401034 |

| | | | |
| --- | --- | --- | --- |
| 0.425778885 | 0.552857114 | 0.580361256 | 0.926472494 |
| 0.308326627 | -0.552746332 | 0.580437123 | 0.926557226 |
| 0.333929672 | 0.55270488 | 0.580465511 | 0.926566163 |
| 0.259849407 | -0.552665962 | 0.580492165 | 0.926572332 |
| 1.552048686 | 0.552587194 | 0.580546113 | 0.926622065 |
| 1.209893524 | -0.552489022 | 0.580613354 | 0.926653876 |
| 0.495993689 | -0.552484028 | 0.580616774 | 0.926653876 |
| 0.125342258 | -0.552436185 | 0.580649545 | 0.926653876 |
| 0.424048377 | 0.552421145 | 0.580659847 | 0.926653876 |
| 2.11964668 | 0.552357514 | 0.580703433 | 0.926653876 |
| 0.250556247 | 0.552343494 | 0.580713037 | 0.926653876 |
| 0.42964688 | 0.552325178 | 0.580725583 | 0.926653876 |
| 0.086467515 | -0.552190104 | 0.580818113 | 0.926703267 |
| 0.188206175 | -0.552185904 | 0.580820991 | 0.926703267 |
| 0.391626508 | -0.552180177 | 0.580824914 | 0.926703267 |
| 0.140996928 | -0.552129444 | 0.58085967 | 0.926722354 |
| 0.236981715 | -0.55206532 | 0.580903601 | 0.926756077 |
| 0.382670844 | 0.552004631 | 0.580945181 | 0.926772056 |
| 0.710897717 | -0.55198416 | 0.580959206 | 0.926772056 |
| 3.234332604 | 0.551934922 | 0.580992941 | 0.926789509 |
| 0.071158173 | 0.551852724 | 0.581049261 | 0.92683533 |
| 0.389738056 | -0.551826459 | 0.581067258 | 0.92683533 |
| 0.276448332 | -0.551790862 | 0.581091649 | 0.926837875 |
| 2.117281945 | 0.551668731 | 0.581175337 | 0.926849925 |
| 1.677043023 | -0.551631228 | 0.581201037 | 0.926849925 |
| 0.300968128 | -0.551542988 | 0.581261507 | 0.926849925 |
| 0.738156351 | 0.551493949 | 0.581295113 | 0.926849925 |
| 0.08178853 | -0.551436953 | 0.581334175 | 0.926849925 |
| 0.353367045 | 0.551343282 | 0.581398374 | 0.926849925 |
| 0.431596467 | -0.551331394 | 0.581406522 | 0.926849925 |
| 0.515388411 | -0.55131016 | 0.581421075 | 0.926849925 |
| 1.576604144 | -0.551307818 | 0.58142268 | 0.926849925 |
| 0.484325137 | -0.551253528 | 0.581459891 | 0.926849925 |
| 2.006596678 | -0.551238983 | 0.58146986 | 0.926849925 |
| 0.07068858 | 0.551211675 | 0.581488578 | 0.926849925 |
| 0.250462094 | -0.551188184 | 0.581504679 | 0.926849925 |
| 2.116274833 | 0.551177313 | 0.581512131 | 0.926849925 |
| 2.614641539 | 0.551169727 | 0.581517331 | 0.926849925 |
| 0.564269722 | -0.551168554 | 0.581518134 | 0.926849925 |
| 1.221221635 | -0.551159909 | 0.58152406 | 0.926849925 |
| 1.763115888 | -0.5511492 | 0.581531401 | 0.926849925 |
| 0.19286318 | -0.551085389 | 0.581575141 | 0.926849925 |
| 1.020555728 | 0.551080335 | 0.581578606 | 0.926849925 |
| 0.372767364 | 0.551039545 | 0.581606566 | 0.926849925 |
| 0.163177162 | -0.550956708 | 0.581663352 | 0.926849925 |

| | | | |
|---|---|---|---|
| 0.28610748 | -0.550951657 | 0.581666815 | 0.926849925 |
| 2.615630778 | 0.550950714 | 0.581667461 | 0.926849925 |
| 1.072294635 | -0.550940591 | 0.581674401 | 0.926849925 |
| 1.533648287 | -0.550915055 | 0.581691907 | 0.926849925 |
| 0.737793468 | -0.550855954 | 0.581732423 | 0.926878159 |
| 2.083848608 | 0.550739018 | 0.581812594 | 0.926901019 |
| 2.494817049 | 0.550737572 | 0.581813584 | 0.926901019 |
| 2.049408321 | -0.550685127 | 0.581849542 | 0.926901019 |
| 2.049408321 | -0.550685127 | 0.581849542 | 0.926901019 |
| 0.628443735 | 0.550578155 | 0.581922887 | 0.926901019 |
| 1.730794912 | -0.550551696 | 0.581941029 | 0.926901019 |
| 1.167249732 | -0.550489642 | 0.58198358 | 0.926901019 |
| 0.674074364 | -0.550441267 | 0.582016751 | 0.926901019 |
| 1.592584208 | 0.550394276 | 0.582048974 | 0.926901019 |
| 1.562307879 | 0.550380532 | 0.582058398 | 0.926901019 |
| 0.626102354 | 0.550351396 | 0.582078379 | 0.926901019 |
| 0.080304935 | 0.550333372 | 0.582090739 | 0.926901019 |
| 0.273610785 | 0.550332157 | 0.582091572 | 0.926901019 |
| 0.256270507 | -0.550326005 | 0.582095791 | 0.926901019 |
| 0.151156069 | 0.550285567 | 0.582123522 | 0.926901019 |
| 0.656136676 | 0.550256886 | 0.582143191 | 0.926901019 |
| 1.168664277 | 0.550256155 | 0.582143692 | 0.926901019 |
| 0.206000424 | -0.550236567 | 0.582157126 | 0.926901019 |
| 0.182963844 | -0.550143241 | 0.58222113 | 0.926966626 |
| 0.074646245 | 0.550072719 | 0.582269498 | 0.927007332 |
| 1.583775235 | -0.550004978 | 0.582315959 | 0.927045 |
| 0.738892869 | -0.549909503 | 0.582381446 | 0.927112953 |
| 1.54218357 | -0.549869352 | 0.582408986 | 0.927120495 |
| 0.612290127 | 0.549787495 | 0.582465136 | 0.927134123 |
| 1.06349137 | 0.54967354 | 0.582543309 | 0.927134123 |
| 1.080043179 | -0.549662443 | 0.582550921 | 0.927134123 |
| 3.236854237 | 0.549640444 | 0.582566013 | 0.927134123 |
| 0.225221329 | 0.549633789 | 0.582570578 | 0.927134123 |
| 2.019086855 | 0.549585094 | 0.582603985 | 0.927134123 |
| 0.127807101 | -0.549582835 | 0.582605535 | 0.927134123 |
| 3.229836967 | -0.549581381 | 0.582606532 | 0.927134123 |
| 1.2207159 | -0.549557703 | 0.582622776 | 0.927134123 |
| 0.292506412 | -0.549496904 | 0.582664489 | 0.927164212 |
| 0.158044612 | 0.54935868 | 0.582759325 | 0.927239249 |
| 1.134116925 | 0.54934764 | 0.582766899 | 0.927239249 |
| 3.237269663 | -0.549328457 | 0.582780062 | 0.927239249 |
| 0.24876441 | 0.549283036 | 0.582811227 | 0.927252548 |
| 0.263774389 | -0.549234742 | 0.582844365 | 0.927268986 |
| 0.226115836 | 0.549181689 | 0.582880769 | 0.927290617 |
| 1.077300483 | 0.549078139 | 0.582951827 | 0.92729185 |

| | | | |
|---|---|---|---|
| 2.707972229 | -0.549010342 | 0.582998352 | 0.92729185 |
| 0.228810887 | 0.549006799 | 0.583000784 | 0.92729185 |
| 3.246101472 | -0.548942288 | 0.583045056 | 0.92729185 |
| 3.246101472 | -0.548942288 | 0.583045056 | 0.92729185 |
| 3.246101472 | -0.548942288 | 0.583045056 | 0.92729185 |
| 0.152059134 | -0.548928966 | 0.583054199 | 0.92729185 |
| 0.332002711 | -0.548914683 | 0.583064001 | 0.92729185 |
| 2.720786784 | -0.548820134 | 0.583128891 | 0.927343562 |
| 0.094248528 | 0.548783492 | 0.583154041 | 0.927343562 |
| 0.758997546 | -0.548767609 | 0.583164942 | 0.927343562 |
| 0.235750942 | 0.548687475 | 0.583219943 | 0.927372712 |
| 0.600905718 | 0.548638742 | 0.583253393 | 0.927372712 |
| 0.478893332 | -0.548631183 | 0.583258582 | 0.927372712 |
| 0.075244784 | 0.548582399 | 0.583292067 | 0.927372712 |
| 1.063937523 | 0.54857475 | 0.583297318 | 0.927372712 |
| 0.31864902 | 0.548527755 | 0.583329577 | 0.927387735 |
| 1.140969854 | -0.54846945 | 0.5833696 | 0.927415101 |
| 0.256790867 | 0.548381058 | 0.58343028 | 0.927427106 |
| 0.474513035 | 0.548330672 | 0.58346487 | 0.927427106 |
| 0.253498226 | -0.548328434 | 0.583466407 | 0.927427106 |
| 0.628276218 | 0.548294462 | 0.583489729 | 0.927427106 |
| 0.287395118 | 0.548292314 | 0.583491204 | 0.927427106 |
| 2.039431881 | -0.548176844 | 0.58357048 | 0.927450715 |
| 0.193825597 | 0.548176346 | 0.583570822 | 0.927450715 |
| 3.23095037 | -0.548171003 | 0.583574491 | 0.927450715 |
| 0.520770515 | 0.548050767 | 0.583657045 | 0.927545659 |
| 0.089236063 | 0.547966474 | 0.583714924 | 0.927561369 |
| 1.069766528 | 0.547941024 | 0.583732399 | 0.927561369 |
| 0.453572216 | -0.547877672 | 0.583775901 | 0.927561369 |
| 0.248419928 | 0.547751877 | 0.583862286 | 0.927561369 |
| 0.096223421 | 0.547740066 | 0.583870397 | 0.927561369 |
| 2.172585539 | -0.547680622 | 0.58391122 | 0.927561369 |
| 1.57018298 | 0.547627118 | 0.583947965 | 0.927561369 |
| 1.071104348 | 0.5476146 | 0.583956562 | 0.927561369 |
| 1.071104348 | 0.5476146 | 0.583956562 | 0.927561369 |
| 0.185924259 | 0.547575614 | 0.583983337 | 0.927561369 |
| 3.233299445 | 0.547574913 | 0.583983819 | 0.927561369 |
| 1.52465207 | 0.547550055 | 0.584000891 | 0.927561369 |
| 1.563483441 | 0.547530799 | 0.584014117 | 0.927561369 |
| 3.230988784 | 0.547495753 | 0.584038187 | 0.927561369 |
| 0.247422488 | -0.547489255 | 0.58404265 | 0.927561369 |
| 2.064456725 | -0.547388785 | 0.584111659 | 0.927561369 |
| 1.209236296 | 0.547355154 | 0.584134759 | 0.927561369 |
| 0.770709685 | 0.547329919 | 0.584152093 | 0.927561369 |
| 3.239836534 | -0.547328686 | 0.584152939 | 0.927561369 |

| | | | |
|---|---|---|---|
| 2.76430897 | 0.547328514 | 0.584153057 | 0.927561369 |
| 0.680748534 | 0.54728747 | 0.584181251 | 0.927561369 |
| 0.378965341 | -0.547217825 | 0.584229091 | 0.927561369 |
| 0.769435632 | -0.547190225 | 0.584248051 | 0.927561369 |
| 1.111710797 | 0.547181674 | 0.584253925 | 0.927561369 |
| 0.486381366 | -0.547101687 | 0.584308873 | 0.927561369 |
| 0.323581108 | 0.547058465 | 0.584338566 | 0.927561369 |
| 0.616454662 | 0.547032247 | 0.584356578 | 0.927561369 |
| 1.567099837 | -0.546986861 | 0.584387759 | 0.927561369 |
| 0.720790197 | 0.546964718 | 0.584402971 | 0.927561369 |
| 3.234467054 | 0.546938138 | 0.584421233 | 0.927561369 |
| 2.022100959 | -0.546920569 | 0.584433304 | 0.927561369 |
| 0.176414933 | 0.546839406 | 0.584489068 | 0.927561369 |
| 1.141407225 | -0.546804167 | 0.58451328 | 0.927561369 |
| 0.380600233 | -0.546794216 | 0.584520117 | 0.927561369 |
| 0.159421301 | -0.546780015 | 0.584529874 | 0.927561369 |
| 0.491097115 | -0.546760002 | 0.584543626 | 0.927561369 |
| 0.153192433 | -0.546757472 | 0.584545364 | 0.927561369 |
| 0.275214843 | -0.546745803 | 0.584553382 | 0.927561369 |
| 3.242338195 | -0.546690656 | 0.584591275 | 0.927561369 |
| 1.925704733 | -0.546675862 | 0.58460144 | 0.927561369 |
| 0.202324724 | 0.546674619 | 0.584602295 | 0.927561369 |
| 0.15471928 | 0.546579703 | 0.584667517 | 0.927599731 |
| 2.094970437 | 0.546498279 | 0.58472347 | 0.927599731 |
| 0.687543856 | -0.546452113 | 0.584755196 | 0.927599731 |
| 1.060235771 | -0.546451455 | 0.584755649 | 0.927599731 |
| 1.675213802 | -0.546439465 | 0.584763889 | 0.927599731 |
| 2.656727888 | 0.546439067 | 0.584764162 | 0.927599731 |
| 0.10830387 | -0.546382524 | 0.58480302 | 0.927599731 |
| 2.669800212 | -0.546373838 | 0.58480899 | 0.927599731 |
| 3.232878722 | 0.546315746 | 0.584848914 | 0.927616627 |
| 0.122412784 | 0.546291945 | 0.584865272 | 0.927616627 |
| 0.49710182 | 0.546239069 | 0.584901614 | 0.92763808 |
| 1.58161059 | 0.54616696 | 0.584951175 | 0.927680496 |
| 0.177394874 | -0.546099892 | 0.584997274 | 0.92770917 |
| 1.503194202 | -0.546074264 | 0.58501489 | 0.92770917 |
| 1.089745651 | 0.546027393 | 0.585047107 | 0.927715971 |
| 1.085560744 | -0.545991652 | 0.585071676 | 0.927715971 |
| 0.590325002 | -0.54596844 | 0.585087632 | 0.927715971 |
| 0.651461057 | 0.545909372 | 0.585128236 | 0.92773911 |
| 0.231713789 | -0.545880823 | 0.585147861 | 0.92773911 |
| 0.086397706 | -0.545825635 | 0.5851858 | 0.927763083 |
| 1.546310102 | -0.545596244 | 0.585343507 | 0.927976928 |
| 0.826915091 | 0.545559008 | 0.585369108 | 0.927981331 |
| 0.313505948 | 0.54533423 | 0.585523666 | 0.928154539 |

| | | | |
|---|---|---|---|
| 0.484035099 | 0.54533371 | 0.585524024 | 0.928154539 |
| 1.11301737 | -0.545268643 | 0.585568767 | 0.928189276 |
| 0.724202623 | -0.545233974 | 0.585592608 | 0.928190879 |
| 0.134250569 | 0.545169389 | 0.585637023 | 0.928224046 |
| 2.671525453 | -0.545021968 | 0.585738409 | 0.928224046 |
| 0.494497226 | 0.544986793 | 0.585762601 | 0.928224046 |
| 0.691461116 | -0.544914027 | 0.585812649 | 0.928224046 |
| 0.236831665 | -0.54489331 | 0.585826897 | 0.928224046 |
| 0.582521847 | -0.544892789 | 0.585827256 | 0.928224046 |
| 0.529922275 | 0.544859988 | 0.585849817 | 0.928224046 |
| 0.077858824 | 0.544856961 | 0.585851899 | 0.928224046 |
| 0.347449006 | -0.544853243 | 0.585854456 | 0.928224046 |
| 2.057572158 | -0.544829919 | 0.585870499 | 0.928224046 |
| 0.426433922 | -0.544807124 | 0.585886179 | 0.928224046 |
| 3.244539856 | -0.544748564 | 0.585926459 | 0.928224046 |
| 1.559809581 | 0.544718318 | 0.585947264 | 0.928224046 |
| 0.094948407 | 0.544708046 | 0.58595433 | 0.928224046 |
| 0.348343561 | -0.544705643 | 0.585955983 | 0.928224046 |
| 0.107718723 | 0.544657122 | 0.58598936 | 0.928226165 |
| 2.070287494 | -0.544584272 | 0.586039475 | 0.928226165 |
| 0.285849378 | -0.544577196 | 0.586044342 | 0.928226165 |
| 0.101280131 | -0.544570947 | 0.586048641 | 0.928226165 |
| 0.229212473 | -0.544453525 | 0.586129421 | 0.928317947 |
| 0.167400358 | -0.54437194 | 0.586185551 | 0.928370682 |
| 0.574032201 | 0.544326591 | 0.586216752 | 0.928383933 |
| 0.096222305 | 0.544262369 | 0.586260939 | 0.928405013 |
| 0.106859423 | -0.544240868 | 0.586275732 | 0.928405013 |
| 3.239797749 | 0.544203844 | 0.586301207 | 0.928409194 |
| 1.307547779 | -0.544146811 | 0.58634045 | 0.928435176 |
| 0.106107085 | 0.544094541 | 0.586376417 | 0.928435547 |
| 1.22875116 | -0.544080098 | 0.586386355 | 0.928435547 |
| 0.421673262 | -0.544028215 | 0.586422057 | 0.928455919 |
| 0.637046554 | -0.543925354 | 0.586492841 | 0.92852538 |
| 0.246991992 | 0.543898089 | 0.586511604 | 0.92852538 |
| 0.419052114 | 0.543775168 | 0.586596199 | 0.928623145 |
| 3.228661852 | 0.543659893 | 0.586675536 | 0.928710353 |
| 2.124736119 | 0.543610735 | 0.586709371 | 0.928710353 |
| 0.856241517 | -0.543586274 | 0.586726207 | 0.928710353 |
| 2.103924658 | -0.543562379 | 0.586742654 | 0.928710353 |
| 0.649221683 | -0.543462547 | 0.586811371 | 0.928727374 |
| 0.893140036 | 0.543451812 | 0.586818761 | 0.928727374 |
| 0.597327137 | 0.5434472 | 0.586821935 | 0.928727374 |
| 0.109871421 | 0.543404159 | 0.586851563 | 0.928738112 |
| 3.232201169 | -0.543333416 | 0.58690026 | 0.928779028 |
| 1.510278277 | -0.543295583 | 0.586926305 | 0.928784093 |

| | | | |
|---|---|---|---|
| 0.258432503 | 0.543254164 | 0.586954819 | 0.928793065 |
| 0.141992465 | 0.543147882 | 0.587027987 | 0.928872695 |
| 0.578724911 | 0.543104759 | 0.587057676 | 0.928883522 |
| 0.163637906 | 0.54281236 | 0.587259002 | 0.929131556 |
| 0.180880213 | 0.542774105 | 0.587285344 | 0.929131556 |
| 1.135701817 | 0.542744336 | 0.587305844 | 0.929131556 |
| 1.135701817 | 0.542744336 | 0.587305844 | 0.929131556 |
| 0.254954027 | 0.542622532 | 0.587389722 | 0.929188548 |
| 3.237019737 | -0.542620679 | 0.587390998 | 0.929188548 |
| 0.559349841 | -0.542592462 | 0.58741043 | 0.929188548 |
| 3.235792819 | -0.542535492 | 0.587449664 | 0.929194175 |
| 0.486403819 | -0.542520928 | 0.587459695 | 0.929194175 |
| 0.251046437 | -0.542405054 | 0.587539498 | 0.929249077 |
| 0.306747956 | -0.542388859 | 0.587550653 | 0.929249077 |
| 0.565819341 | 0.542334481 | 0.587588106 | 0.929249077 |
| 0.49140798 | -0.542310145 | 0.587604868 | 0.929249077 |
| 0.53938843 | -0.542206764 | 0.587676076 | 0.929249077 |
| 0.705316327 | -0.542197282 | 0.587682607 | 0.929249077 |
| 0.473471872 | -0.542192908 | 0.58768562 | 0.929249077 |
| 0.24957019 | -0.542181337 | 0.587693591 | 0.929249077 |
| 0.416985442 | 0.542130097 | 0.587728887 | 0.929249077 |
| 0.252030335 | -0.542122092 | 0.587734401 | 0.929249077 |
| 0.532485348 | -0.542105525 | 0.587745813 | 0.929249077 |
| 3.231647599 | -0.542046226 | 0.587786662 | 0.929257827 |
| 0.423858559 | -0.542031134 | 0.587797059 | 0.929257827 |
| 0.322486793 | -0.541986595 | 0.587827741 | 0.9292702 |
| 0.364179078 | -0.541931306 | 0.587865829 | 0.92929428 |
| 0.106304306 | -0.541893648 | 0.587891773 | 0.929294671 |
| 2.626826107 | 0.541864594 | 0.587911789 | 0.929294671 |
| 0.169865402 | -0.54182055 | 0.587942133 | 0.929306506 |
| 0.372846542 | -0.541691728 | 0.588030889 | 0.929410663 |
| 3.234374064 | 0.541639005 | 0.588067216 | 0.929416901 |
| 0.350180947 | 0.541619647 | 0.588080555 | 0.929416901 |
| 2.691267569 | 0.541565742 | 0.588117697 | 0.929439474 |
| 1.664158556 | -0.541469156 | 0.588184252 | 0.929463181 |
| 0.27436634 | 0.541461004 | 0.588189869 | 0.929463181 |
| 0.777253981 | 0.541425684 | 0.588214208 | 0.929463181 |
| 0.09957637 | -0.54141127 | 0.588224141 | 0.929463181 |
| 0.450260263 | -0.541277122 | 0.588316587 | 0.929560446 |
| 1.576446051 | 0.541255596 | 0.588331422 | 0.929560446 |
| 1.680757978 | 0.541197701 | 0.588371322 | 0.929565076 |
| 0.212853628 | -0.541177181 | 0.588385464 | 0.929565076 |
| 2.071075646 | -0.541151822 | 0.588402942 | 0.929565076 |
| 0.526502175 | -0.541010913 | 0.588500061 | 0.929668818 |
| 1.241550581 | -0.540990197 | 0.58851434 | 0.929668818 |

| | | | |
|---|---|---|---|
| 1.092417116 | -0.540939752 | 0.58854911 | 0.929674683 |
| 1.090150353 | -0.540918463 | 0.588563784 | 0.929674683 |
| 0.40067793 | 0.540872743 | 0.5885953 | 0.929688345 |
| 0.203950738 | 0.540756465 | 0.588675454 | 0.929778828 |
| 0.191735688 | -0.540672524 | 0.58873332 | 0.92979083 |
| 0.29455507 | 0.540664116 | 0.588739116 | 0.92979083 |
| 0.529917194 | 0.540622602 | 0.588767736 | 0.92979083 |
| 1.633009616 | 0.540612751 | 0.588774527 | 0.92979083 |
| 0.146779707 | -0.540509696 | 0.588845576 | 0.929866914 |
| 3.230950247 | -0.540279619 | 0.589004212 | 0.930064803 |
| 1.105190058 | -0.540261593 | 0.589016641 | 0.930064803 |
| 0.792386344 | -0.540149755 | 0.58909376 | 0.930113685 |
| 2.612621492 | 0.540119528 | 0.589114605 | 0.930113685 |
| 1.046516017 | -0.540117172 | 0.589116229 | 0.930113685 |
| 0.650915513 | 0.540082744 | 0.58913997 | 0.930115051 |
| 0.226148007 | 0.539968984 | 0.589218423 | 0.930157939 |
| 0.107444503 | -0.539951064 | 0.589230781 | 0.930157939 |
| 0.351211082 | -0.539943832 | 0.589235769 | 0.930157939 |
| 0.10157066 | 0.539881857 | 0.589278511 | 0.930189296 |
| 0.228129355 | 0.539825197 | 0.589317588 | 0.930214866 |
| 0.271466952 | -0.539687073 | 0.589412857 | 0.930239548 |
| 2.691011963 | -0.539636668 | 0.589447624 | 0.930239548 |
| 2.691011963 | -0.539636668 | 0.589447624 | 0.930239548 |
| 2.691011963 | -0.539636668 | 0.589447624 | 0.930239548 |
| 2.691011963 | -0.539636668 | 0.589447624 | 0.930239548 |
| 0.274657539 | 0.539503803 | 0.589539273 | 0.930348074 |
| 0.455936912 | 0.539438507 | 0.589584317 | 0.930383045 |
| 1.607099667 | 0.539327026 | 0.589661224 | 0.930468293 |
| 1.532741461 | 0.539289795 | 0.58968691 | 0.930472712 |
| 0.121484805 | 0.539177279 | 0.589764536 | 0.930559086 |
| 0.312941183 | 0.539057998 | 0.589846836 | 0.930563051 |
| 0.314622984 | -0.53896356 | 0.589911999 | 0.930563051 |
| 0.326798212 | 0.538944431 | 0.589925199 | 0.930563051 |
| 2.676172177 | 0.538919787 | 0.589942204 | 0.930563051 |
| 0.385122568 | 0.538869068 | 0.589977202 | 0.930563051 |
| 0.514339954 | 0.53886466 | 0.589980243 | 0.930563051 |
| 1.937069991 | -0.538842983 | 0.589995202 | 0.930563051 |
| 0.238695532 | -0.538757532 | 0.59005417 | 0.930563051 |
| 0.380155768 | -0.538723699 | 0.590077518 | 0.930563051 |
| 0.063625815 | 0.538696833 | 0.590096059 | 0.930563051 |
| 0.361436676 | -0.53866284 | 0.590119519 | 0.930563051 |
| 1.426513881 | 0.538662649 | 0.590119651 | 0.930563051 |
| 1.426513881 | 0.538662649 | 0.590119651 | 0.930563051 |
| 0.293989029 | -0.538631124 | 0.590141407 | 0.930563051 |
| 0.297048449 | -0.538627792 | 0.590143707 | 0.930563051 |

| | | | |
|---|---|---|---|
| 3.236659302 | -0.538623449 | 0.590146704 | 0.930563051 |
| 2.080533841 | -0.53860978 | 0.590156138 | 0.930563051 |
| 3.227685695 | -0.538503793 | 0.590229288 | 0.930642301 |
| 1.533234989 | -0.538384081 | 0.590311915 | 0.930719646 |
| 0.438047579 | -0.538366392 | 0.590324124 | 0.930719646 |
| 0.466382551 | 0.538286276 | 0.590379424 | 0.930756691 |
| 1.13813265 | 0.53823039 | 0.590418002 | 0.930756691 |
| 1.319370312 | -0.538229491 | 0.590418622 | 0.930756691 |
| 2.636206298 | -0.538199697 | 0.59043919 | 0.930756691 |
| 2.648528475 | 0.538127643 | 0.590488929 | 0.930799011 |
| 0.318196286 | -0.537951163 | 0.590610765 | 0.930938661 |
| 0.382677842 | 0.537932985 | 0.590623315 | 0.930938661 |
| 0.499123318 | 0.537882755 | 0.590657995 | 0.930942239 |
| 0.117100861 | 0.537826951 | 0.590696524 | 0.930942239 |
| 0.089497568 | 0.537795378 | 0.590718324 | 0.930942239 |
| 1.702137378 | -0.537712362 | 0.590775643 | 0.930942239 |
| 2.730755045 | -0.537706593 | 0.590779627 | 0.930942239 |
| 0.147548498 | 0.537704172 | 0.590781299 | 0.930942239 |
| 0.097656311 | -0.537679675 | 0.590798214 | 0.930942239 |
| 3.235160812 | -0.5376644 | 0.590808761 | 0.930942239 |
| 1.554692432 | -0.537625084 | 0.590835909 | 0.930948937 |
| 1.084497594 | -0.537570576 | 0.590873549 | 0.930959188 |
| 1.572279205 | -0.537532601 | 0.590899772 | 0.930959188 |
| 2.096442452 | 0.537484128 | 0.590933246 | 0.930959188 |
| 0.161835151 | 0.537435876 | 0.590966568 | 0.930959188 |
| 0.76440749 | -0.537413921 | 0.59098173 | 0.930959188 |
| 0.237245653 | -0.537404426 | 0.590988287 | 0.930959188 |
| 1.521064772 | 0.537383562 | 0.591002696 | 0.930959188 |
| 3.235018692 | -0.537287353 | 0.59106914 | 0.931027782 |
| 0.226860324 | 0.537235844 | 0.591104715 | 0.931047747 |
| 1.03913837 | -0.537186485 | 0.591138806 | 0.931063742 |
| 0.442767885 | 0.537140987 | 0.591170231 | 0.931063742 |
| 0.261042644 | -0.537093433 | 0.591203076 | 0.931063742 |
| 0.8896039 | 0.537072121 | 0.591217797 | 0.931063742 |
| 1.177339362 | -0.537055368 | 0.591229369 | 0.931063742 |
| 0.558982754 | 0.536944776 | 0.591305761 | 0.931147977 |
| 0.56041707 | 0.53668242 | 0.591487002 | 0.931377238 |
| 2.713314519 | -0.536642597 | 0.591514514 | 0.931377238 |
| 0.522790823 | -0.536562616 | 0.591569773 | 0.931377238 |
| 0.209944944 | -0.536551807 | 0.591577241 | 0.931377238 |
| 0.239637055 | -0.536504452 | 0.59160996 | 0.931377238 |
| 0.159004433 | -0.536449352 | 0.591648031 | 0.931377238 |
| 1.121131576 | 0.536434167 | 0.591658523 | 0.931377238 |
| 0.111643373 | 0.536410287 | 0.591675023 | 0.931377238 |
| 0.774760619 | -0.536409524 | 0.59167555 | 0.931377238 |

| | | | |
|---|---|---|---|
| 0.278763255 | -0.536402471 | 0.591680424 | 0.931377238 |
| 2.13791806 | 0.53636097 | 0.5917091 | 0.931382127 |
| 0.31579236 | 0.536290617 | 0.591757715 | 0.931382127 |
| 3.238403245 | 0.536273613 | 0.591769464 | 0.931382127 |
| 0.20470388 | 0.536265369 | 0.591775161 | 0.931382127 |
| 0.175317045 | -0.536212271 | 0.591811853 | 0.931403822 |
| 2.652299954 | -0.536120046 | 0.591875587 | 0.93146436 |
| 0.413997765 | -0.536089108 | 0.591896968 | 0.93146436 |
| 0.248470015 | 0.536057157 | 0.591919048 | 0.93146436 |
| 0.386516568 | 0.535985147 | 0.591968816 | 0.931490735 |
| 0.333491177 | -0.535938654 | 0.592000949 | 0.931490735 |
| 0.720384437 | -0.535923345 | 0.592011529 | 0.931490735 |
| 0.245723704 | 0.535880822 | 0.592040919 | 0.931490735 |
| 0.535440562 | 0.535844947 | 0.592065715 | 0.931490735 |
| 1.156981587 | 0.535809894 | 0.592089944 | 0.931490735 |
| 0.079901241 | -0.535800869 | 0.592096182 | 0.931490735 |
| 0.372651644 | 0.535726058 | 0.592147892 | 0.931536041 |
| 0.732687247 | -0.535623878 | 0.592218523 | 0.931577064 |
| 1.068998299 | 0.535573771 | 0.59225316 | 0.931577064 |
| 0.375448392 | 0.535560995 | 0.592261992 | 0.931577064 |
| 2.652066472 | 0.535555749 | 0.592265619 | 0.931577064 |
| 0.390436579 | -0.535491776 | 0.592309843 | 0.931587092 |
| 0.667185394 | -0.535480238 | 0.59231782 | 0.931587092 |
| 1.256531264 | -0.53538346 | 0.592384725 | 0.93165628 |
| 2.65754899 | 0.535349343 | 0.592408312 | 0.931657338 |
| 0.272134623 | 0.535283179 | 0.592454056 | 0.93169324 |
| 0.283279717 | -0.535196862 | 0.592513736 | 0.931697304 |
| 1.636966711 | -0.535182373 | 0.592523754 | 0.931697304 |
| 1.084730731 | -0.535169438 | 0.592532698 | 0.931697304 |
| 0.433732195 | -0.535146869 | 0.592548302 | 0.931697304 |
| 0.758128368 | -0.535066393 | 0.592603948 | 0.931724872 |
| 0.162737591 | 0.535054173 | 0.592612398 | 0.931724872 |
| 0.441972275 | -0.535022087 | 0.592634584 | 0.931724872 |
| 0.318744057 | -0.534877856 | 0.592734322 | 0.931727627 |
| 0.111357311 | -0.53480778 | 0.592782782 | 0.931727627 |
| 0.110448971 | -0.53479238 | 0.592793433 | 0.931727627 |
| 0.322494587 | -0.534757564 | 0.592817511 | 0.931727627 |
| 0.651502673 | 0.534741472 | 0.59282864 | 0.931727627 |
| 0.38370036 | -0.534733757 | 0.592833975 | 0.931727627 |
| 0.354768036 | -0.534729629 | 0.59283683 | 0.931727627 |
| 1.112568548 | 0.534722614 | 0.592841681 | 0.931727627 |
| 3.235514709 | 0.534721312 | 0.592842582 | 0.931727627 |
| 0.167726193 | 0.534653549 | 0.592889447 | 0.931757365 |
| 3.238082939 | 0.534627682 | 0.592907338 | 0.931757365 |
| 0.524885578 | -0.534578886 | 0.592941087 | 0.931774387 |

| | | | |
|---|---|---|---|
| 0.174281186 | -0.534464788 | 0.593020005 | 0.93184684 |
| 0.2490989 | -0.534445956 | 0.593033031 | 0.93184684 |
| 0.349997606 | -0.534330224 | 0.593113085 | 0.931911724 |
| 1.028787504 | 0.534319988 | 0.593120165 | 0.931911724 |
| 1.288542374 | 0.534222328 | 0.593187723 | 0.931945202 |
| 0.477105708 | 0.534146425 | 0.593240232 | 0.931945202 |
| 0.33189011 | -0.534138169 | 0.593245944 | 0.931945202 |
| 1.616469267 | 0.534125995 | 0.593254366 | 0.931945202 |
| 0.245760543 | -0.534027069 | 0.593322806 | 0.931945202 |
| 1.603441287 | -0.533977529 | 0.593357081 | 0.931945202 |
| 1.588388073 | -0.533961966 | 0.593367848 | 0.931945202 |
| 0.240370662 | 0.53385979 | 0.593438543 | 0.931945202 |
| 0.493482714 | 0.53385022 | 0.593445165 | 0.931945202 |
| 2.617907053 | 0.533835898 | 0.593455075 | 0.931945202 |
| 0.320548961 | -0.533815797 | 0.593468983 | 0.931945202 |
| 0.433896667 | -0.533798935 | 0.593480651 | 0.931945202 |
| 1.516815633 | 0.533792553 | 0.593485067 | 0.931945202 |
| 1.516815633 | 0.533792553 | 0.593485067 | 0.931945202 |
| 2.610907744 | -0.533697119 | 0.593551103 | 0.931945202 |
| 1.23822925 | 0.533657206 | 0.593578722 | 0.931945202 |
| 1.152390244 | -0.53365034 | 0.593583473 | 0.931945202 |
| 1.082981645 | 0.533636517 | 0.593593039 | 0.931945202 |
| 3.238053409 | 0.533536355 | 0.593662352 | 0.931945202 |
| 1.605748301 | -0.533460245 | 0.593715024 | 0.931945202 |
| 0.425601335 | -0.533418917 | 0.593743625 | 0.931945202 |
| 2.559734468 | -0.533407194 | 0.593751739 | 0.931945202 |
| 2.107394351 | -0.533373574 | 0.593775006 | 0.931945202 |
| 1.121473303 | -0.533365243 | 0.593780772 | 0.931945202 |
| 0.58058363 | -0.533312155 | 0.593817515 | 0.931945202 |
| 0.140417052 | -0.533280259 | 0.593839591 | 0.931945202 |
| 3.238003094 | -0.533242317 | 0.593865852 | 0.931945202 |
| 0.645886873 | 0.533217357 | 0.593883128 | 0.931945202 |
| 2.662889717 | 0.533199589 | 0.593895426 | 0.931945202 |
| 3.2318022 | -0.533184688 | 0.59390574 | 0.931945202 |
| 3.23008742 | -0.533152962 | 0.5939277 | 0.931945202 |
| 0.237129139 | 0.533104403 | 0.593961312 | 0.931945202 |
| 0.389281178 | -0.533086539 | 0.593973677 | 0.931945202 |
| 1.270135191 | 0.53306108 | 0.5939913 | 0.931945202 |
| 1.270135191 | 0.53306108 | 0.5939913 | 0.931945202 |
| 3.233805363 | -0.533036019 | 0.594008647 | 0.931945202 |
| 1.532413056 | 0.533003465 | 0.594031182 | 0.931945202 |
| 3.23088405 | -0.532984615 | 0.59404423 | 0.931945202 |
| 0.566433812 | -0.532977946 | 0.594048847 | 0.931945202 |
| 3.243674211 | -0.532964239 | 0.594058336 | 0.931945202 |
| 1.124680935 | 0.532914191 | 0.594092982 | 0.931963595 |

| | | | |
|---|---|---|---|
| 0.475451326 | 0.532864911 | 0.594127096 | 0.931981152 |
| 0.496661266 | 0.532772983 | 0.594190738 | 0.932015228 |
| 2.104554142 | -0.532767309 | 0.594194666 | 0.932015228 |
| 3.239418292 | -0.532574495 | 0.594328162 | 0.9320287 |
| 0.289766896 | -0.532546463 | 0.594347571 | 0.9320287 |
| 0.133068804 | -0.532494009 | 0.59438389 | 0.9320287 |
| 2.01321716 | 0.532492731 | 0.594384775 | 0.9320287 |
| 0.336699411 | 0.532407911 | 0.594443507 | 0.9320287 |
| 0.616948125 | 0.532391473 | 0.59445489 | 0.9320287 |
| 2.710908168 | -0.532388126 | 0.594457207 | 0.9320287 |
| 0.46843401 | -0.532366902 | 0.594471904 | 0.9320287 |
| 0.514004659 | -0.532356809 | 0.594478893 | 0.9320287 |
| 1.581364353 | 0.53233919 | 0.594491094 | 0.9320287 |
| 0.342572729 | -0.532291403 | 0.594524186 | 0.9320287 |
| 0.342572729 | -0.532291403 | 0.594524186 | 0.9320287 |
| 0.342572729 | -0.532291403 | 0.594524186 | 0.9320287 |
| 0.342572729 | -0.532291403 | 0.594524186 | 0.9320287 |
| 1.67760466 | 0.532178647 | 0.594602271 | 0.932082269 |
| 0.434543523 | -0.532174746 | 0.594604972 | 0.932082269 |
| 1.611383045 | 0.532137931 | 0.594630468 | 0.932082269 |
| 0.182073278 | -0.532109647 | 0.594650056 | 0.932082269 |
| 3.238062285 | 0.532040997 | 0.594697601 | 0.932120859 |
| 0.18305265 | 0.53186805 | 0.594817387 | 0.93227267 |
| 3.231644633 | -0.531780552 | 0.594877994 | 0.932302248 |
| 0.665345878 | -0.531774596 | 0.59488212 | 0.932302248 |
| 1.561751678 | 0.531614456 | 0.594993051 | 0.932354084 |
| 2.663556608 | -0.531595792 | 0.59500598 | 0.932354084 |
| 0.413518579 | 0.531550252 | 0.595037528 | 0.932354084 |
| 1.611303733 | 0.53146338 | 0.595097711 | 0.932354084 |
| 0.216913587 | 0.531447297 | 0.595108853 | 0.932354084 |
| 0.185986428 | 0.531390108 | 0.595148475 | 0.932354084 |
| 0.141847997 | 0.531385824 | 0.595151443 | 0.932354084 |
| 0.16349671 | -0.531373812 | 0.595159765 | 0.932354084 |
| 0.270515998 | 0.531373034 | 0.595160304 | 0.932354084 |
| 2.654332171 | -0.531353244 | 0.595174016 | 0.932354084 |
| 1.171338235 | -0.531320382 | 0.595196784 | 0.932354084 |
| 0.066372499 | 0.531309316 | 0.595204451 | 0.932354084 |
| 3.233439115 | -0.531223643 | 0.595263811 | 0.932354084 |
| 0.160131954 | -0.531211982 | 0.595271891 | 0.932354084 |
| 0.174158813 | -0.531204326 | 0.595277196 | 0.932354084 |
| 0.34507349 | 0.531177989 | 0.595295444 | 0.932354084 |
| 0.550457704 | 0.531100478 | 0.595349153 | 0.932354084 |
| 1.107211894 | 0.531022457 | 0.595403217 | 0.932354084 |
| 2.640827047 | -0.531006257 | 0.595414443 | 0.932354084 |
| 1.113183344 | -0.531004513 | 0.595415652 | 0.932354084 |

| | | | |
| --- | --- | --- | --- |
| 1.540704049 | 0.531000362 | 0.595418528 | 0.932354084 |
| 1.063926592 | 0.530967441 | 0.595441341 | 0.932354084 |
| 0.410460128 | -0.530933728 | 0.595464704 | 0.932354084 |
| 0.361478588 | -0.530866564 | 0.595511249 | 0.932354084 |
| 3.230079347 | -0.530859236 | 0.595516328 | 0.932354084 |
| 2.048619315 | -0.530781776 | 0.59557001 | 0.932354084 |
| 0.08441622 | 0.530768886 | 0.595578944 | 0.932354084 |
| 2.67466271 | -0.530758922 | 0.595585849 | 0.932354084 |
| 0.601429855 | 0.530748069 | 0.595593371 | 0.932354084 |
| 0.309611675 | 0.530707299 | 0.595621627 | 0.932354084 |
| 0.348784384 | 0.530693029 | 0.595631517 | 0.932354084 |
| 1.49896877 | 0.530626894 | 0.595677355 | 0.932354084 |
| 1.10414238 | 0.530480947 | 0.595778516 | 0.932354084 |
| 1.026235067 | -0.530407692 | 0.595829294 | 0.932354084 |
| 1.026235067 | -0.530407692 | 0.595829294 | 0.932354084 |
| 1.026235067 | -0.530407692 | 0.595829294 | 0.932354084 |
| 0.678698729 | 0.530407635 | 0.595829334 | 0.932354084 |
| 0.509464124 | 0.530390051 | 0.595841523 | 0.932354084 |
| 3.236523239 | -0.530383038 | 0.595846384 | 0.932354084 |
| 0.68888855 | 0.530375237 | 0.595851792 | 0.932354084 |
| 0.159346582 | -0.530340385 | 0.595875951 | 0.932354084 |
| 0.075019739 | -0.530336963 | 0.595878324 | 0.932354084 |
| 0.704487981 | 0.530269964 | 0.595924768 | 0.932354994 |
| 0.704487981 | 0.530269964 | 0.595924768 | 0.932354994 |
| 0.364854643 | 0.530078494 | 0.59605751 | 0.93251567 |
| 1.633303849 | -0.529938849 | 0.596154329 | 0.93251567 |
| 0.524538399 | -0.529927221 | 0.596162392 | 0.93251567 |
| 0.415183352 | -0.529878734 | 0.596196011 | 0.93251567 |
| 0.730777504 | 0.529860219 | 0.596208849 | 0.93251567 |
| 0.831473749 | -0.529849812 | 0.596216065 | 0.93251567 |
| 2.631794533 | -0.52976512 | 0.596274792 | 0.93251567 |
| 1.05398194 | 0.529757101 | 0.596280352 | 0.93251567 |
| 1.567572935 | 0.529691643 | 0.596325743 | 0.93251567 |
| 1.111607224 | 0.529680746 | 0.5963333 | 0.93251567 |
| 0.423606972 | -0.529659483 | 0.596348045 | 0.93251567 |
| 3.232596484 | 0.52963145 | 0.596367484 | 0.93251567 |
| 2.102278612 | 0.529532562 | 0.596436063 | 0.93251567 |
| 1.597201027 | -0.52950313 | 0.596456474 | 0.93251567 |
| 1.597201027 | -0.52950313 | 0.596456474 | 0.93251567 |
| 3.231278027 | 0.529496564 | 0.596461027 | 0.93251567 |
| 0.4140357 | -0.529468795 | 0.596480286 | 0.93251567 |
| 1.091780732 | 0.52946539 | 0.596482647 | 0.93251567 |
| 1.942065512 | -0.529437897 | 0.596501715 | 0.93251567 |
| 2.736526405 | 0.529423903 | 0.59651142 | 0.93251567 |
| 3.234578649 | 0.529412138 | 0.59651958 | 0.93251567 |

| | | | |
| --- | --- | --- | --- |
| 0.21527286 | 0.529394159 | 0.596532049 | 0.93251567 |
| 2.626518107 | -0.529333585 | 0.596574061 | 0.93254549 |
| 0.807369204 | -0.529275187 | 0.596614566 | 0.932561986 |
| 0.08659251 | -0.529252231 | 0.596630488 | 0.932561986 |
| 1.515844997 | -0.529195308 | 0.596669972 | 0.932587848 |
| 0.148108546 | -0.529079849 | 0.59675006 | 0.932641506 |
| 1.561227409 | 0.529079677 | 0.596750179 | 0.932641506 |
| 1.135613655 | 0.529014695 | 0.596795256 | 0.932676104 |
| 0.285609072 | 0.528863589 | 0.596900082 | 0.932751739 |
| 0.112999703 | 0.528856495 | 0.596905003 | 0.932751739 |
| 0.744455894 | -0.528844163 | 0.596913559 | 0.932751739 |
| 1.561773218 | 0.528812654 | 0.596935419 | 0.932751739 |
| 2.6873341 | 0.528606628 | 0.597078361 | 0.932939242 |
| 1.624881665 | 0.52854895 | 0.597118382 | 0.932946226 |
| 0.312315703 | -0.528534046 | 0.597128723 | 0.932946226 |
| 2.653882513 | -0.528461756 | 0.597178884 | 0.932952149 |
| 0.23374509 | 0.528447491 | 0.597188783 | 0.932952149 |
| 1.036849329 | -0.528429375 | 0.597201354 | 0.932952149 |
| 3.233057696 | -0.528226116 | 0.597342405 | 0.933066102 |
| 0.110289698 | 0.528177261 | 0.597376311 | 0.933066102 |
| 0.159457286 | 0.528136058 | 0.597404905 | 0.933066102 |
| 1.102506164 | 0.528116583 | 0.597418422 | 0.933066102 |
| 0.672087555 | 0.528109221 | 0.597423531 | 0.933066102 |
| 3.23495721 | -0.528108678 | 0.597423908 | 0.933066102 |
| 0.178846468 | -0.528092781 | 0.597434941 | 0.933066102 |
| 0.160098215 | 0.527975612 | 0.597516263 | 0.933125562 |
| 0.276796765 | -0.527947803 | 0.597535565 | 0.933125562 |
| 3.228339202 | -0.527920791 | 0.597554314 | 0.933125562 |
| 2.712985838 | -0.527905661 | 0.597564815 | 0.933125562 |
| 0.279703534 | 0.52784376 | 0.597607782 | 0.933144701 |
| 3.228409727 | 0.527821874 | 0.597622974 | 0.933144701 |
| 1.64638547 | 0.527762735 | 0.597664025 | 0.933156094 |
| 3.243958504 | -0.527726741 | 0.597689011 | 0.933156094 |
| 2.614679966 | 0.527659627 | 0.5977356 | 0.933156094 |
| 0.186603814 | 0.527643921 | 0.597746503 | 0.933156094 |
| 0.111342429 | 0.527641446 | 0.597748221 | 0.933156094 |
| 0.76856564 | -0.527544139 | 0.597815773 | 0.933156094 |
| 0.112559574 | -0.527535224 | 0.597821962 | 0.933156094 |
| 0.573993523 | 0.527492924 | 0.597851329 | 0.933156094 |
| 2.070509192 | 0.52738528 | 0.597926064 | 0.933156094 |
| 1.117654648 | 0.527374126 | 0.597933808 | 0.933156094 |
| 0.183699669 | -0.527368488 | 0.597937722 | 0.933156094 |
| 2.193336812 | 0.527353833 | 0.597947897 | 0.933156094 |
| 0.691878245 | -0.527330762 | 0.597963915 | 0.933156094 |
| 0.183054018 | -0.527288365 | 0.597993353 | 0.933156094 |

| | | | |
| --- | --- | --- | --- |
| 0.159448344 | -0.527269294 | 0.598006594 | 0.933156094 |
| 0.179273676 | -0.527252241 | 0.598018435 | 0.933156094 |
| 1.142665393 | -0.52724119 | 0.598026108 | 0.933156094 |
| 1.113493828 | 0.527188538 | 0.598062667 | 0.933156094 |
| 1.051446309 | -0.52718324 | 0.598066346 | 0.933156094 |
| 3.239554377 | -0.526989778 | 0.598200687 | 0.933329887 |
| 1.616358183 | -0.526882677 | 0.598275065 | 0.933410114 |
| 3.235878465 | -0.526832048 | 0.598310226 | 0.933418656 |
| 0.531767354 | 0.526808679 | 0.598326455 | 0.933418656 |
| 0.34934179 | -0.526706046 | 0.598397737 | 0.933464255 |
| 2.032594009 | 0.526639322 | 0.59844408 | 0.933464255 |
| 0.206794787 | -0.526609058 | 0.5984651 | 0.933464255 |
| 0.464569631 | 0.526553703 | 0.598503549 | 0.933464255 |
| 1.517770731 | 0.526536812 | 0.598515282 | 0.933464255 |
| 0.593510691 | -0.526433591 | 0.598586982 | 0.933464255 |
| 1.633936389 | -0.526390838 | 0.59861668 | 0.933464255 |
| 1.308225308 | -0.526293608 | 0.598684224 | 0.933464255 |
| 1.303005916 | -0.526249087 | 0.598715152 | 0.933464255 |
| 2.622018249 | 0.526201624 | 0.598748126 | 0.933464255 |
| 0.214703974 | -0.526190971 | 0.598755526 | 0.933464255 |
| 2.663954252 | 0.526174718 | 0.598766818 | 0.933464255 |
| 0.284713277 | 0.526154848 | 0.598780623 | 0.933464255 |
| 2.631393867 | 0.526150025 | 0.598783974 | 0.933464255 |
| 2.683421399 | 0.52610264 | 0.598816895 | 0.933464255 |
| 0.316977779 | -0.526016391 | 0.598876819 | 0.933464255 |
| 1.622644292 | -0.525996138 | 0.59889089 | 0.933464255 |
| 0.579840924 | 0.525925515 | 0.598939961 | 0.933464255 |
| 0.489078794 | -0.525918623 | 0.598944749 | 0.933464255 |
| 3.239596915 | -0.525866166 | 0.598981199 | 0.933464255 |
| 0.187006848 | 0.525853265 | 0.598990163 | 0.933464255 |
| 0.314436707 | -0.525841723 | 0.598998182 | 0.933464255 |
| 0.106657438 | -0.525786191 | 0.59903677 | 0.933464255 |
| 0.836849264 | -0.52576855 | 0.599049028 | 0.933464255 |
| 0.379028741 | 0.525758406 | 0.599056078 | 0.933464255 |
| 0.737819482 | 0.525735499 | 0.599071995 | 0.933464255 |
| 0.385752094 | -0.525695705 | 0.599099648 | 0.933464255 |
| 0.111865678 | -0.525657405 | 0.599126264 | 0.933464255 |
| 0.457963755 | 0.525614703 | 0.599155939 | 0.933464255 |
| 0.124370917 | 0.525590564 | 0.599172714 | 0.933464255 |
| 2.043544502 | 0.5255458 | 0.599203824 | 0.933464255 |
| 0.843769042 | -0.525504487 | 0.599232535 | 0.933464255 |
| 0.485515545 | -0.525432593 | 0.599282501 | 0.933464255 |
| 0.582459157 | -0.52538538 | 0.599315315 | 0.933464255 |
| 0.525408956 | -0.525370759 | 0.599325477 | 0.933464255 |
| 0.343551182 | 0.525346155 | 0.599342577 | 0.933464255 |

| | | | |
| --- | --- | --- | --- |
| 0.95920353 | 0.525333091 | 0.599351658 | 0.933464255 |
| 2.061204208 | 0.525277224 | 0.599390488 | 0.933464255 |
| 2.073449753 | 0.525148568 | 0.599479915 | 0.933464255 |
| 0.396252144 | -0.525025286 | 0.599565613 | 0.933464255 |
| 0.381730386 | -0.524991906 | 0.599588818 | 0.933464255 |
| 3.237020441 | 0.524989336 | 0.599590605 | 0.933464255 |
| 0.112953884 | -0.524900387 | 0.599652441 | 0.933464255 |
| 0.134402716 | 0.524893547 | 0.599657196 | 0.933464255 |
| 0.312033793 | 0.524882732 | 0.599664714 | 0.933464255 |
| 1.581236301 | -0.524881013 | 0.59966591 | 0.933464255 |
| 1.521715398 | 0.524811499 | 0.599714237 | 0.933464255 |
| 0.194199587 | -0.524793334 | 0.599726866 | 0.933464255 |
| 3.233672163 | 0.524764813 | 0.599746695 | 0.933464255 |
| 0.201218275 | 0.524691463 | 0.599797693 | 0.933464255 |
| 0.391400044 | -0.524669664 | 0.599812849 | 0.933464255 |
| 0.606894314 | 0.524653709 | 0.599823943 | 0.933464255 |
| 1.045830199 | -0.524598403 | 0.599862397 | 0.933464255 |
| 0.342879233 | 0.524453318 | 0.599963281 | 0.933464255 |
| 0.103317531 | 0.52443447 | 0.599976387 | 0.933464255 |
| 0.54109047 | -0.524423375 | 0.599984102 | 0.933464255 |
| 0.117403042 | -0.524411479 | 0.599992374 | 0.933464255 |
| 2.063805284 | 0.524395891 | 0.600003214 | 0.933464255 |
| 0.30135876 | 0.524390643 | 0.600006863 | 0.933464255 |
| 3.234591504 | -0.524382269 | 0.600012686 | 0.933464255 |
| 0.187586321 | 0.524364761 | 0.600024861 | 0.933464255 |
| 0.530817162 | -0.524351474 | 0.600034101 | 0.933464255 |
| 0.673681719 | 0.524315182 | 0.600059339 | 0.933464255 |
| 0.539992497 | -0.524306416 | 0.600065435 | 0.933464255 |
| 0.080652791 | -0.524269457 | 0.600091138 | 0.933464255 |
| 0.308097766 | -0.524248224 | 0.600105903 | 0.933464255 |
| 0.459078392 | -0.524239398 | 0.600112041 | 0.933464255 |
| 1.590960956 | -0.52421933 | 0.600125998 | 0.933464255 |
| 0.216067234 | 0.524175158 | 0.600156718 | 0.933464255 |
| 2.664255266 | -0.524173391 | 0.600157946 | 0.933464255 |
| 1.23329206 | -0.52415787 | 0.600168741 | 0.933464255 |
| 0.717274733 | -0.524152781 | 0.60017228 | 0.933464255 |
| 0.291601366 | 0.524140878 | 0.600180559 | 0.933464255 |
| 0.38735744 | 0.52410708 | 0.600204064 | 0.933464255 |
| 0.832768013 | 0.524082736 | 0.600220996 | 0.933464255 |
| 0.095308496 | -0.524035425 | 0.600253901 | 0.933464255 |
| 1.133423898 | 0.523951551 | 0.600312238 | 0.933464255 |
| 1.133023106 | -0.523944263 | 0.600317307 | 0.933464255 |
| 0.565989454 | -0.523870154 | 0.600368855 | 0.933464255 |
| 0.565989454 | -0.523870154 | 0.600368855 | 0.933464255 |
| 1.145272078 | -0.523812943 | 0.60040865 | 0.933464255 |

| | | | |
|---|---|---|---|
| 0.76096999 | 0.523798596 | 0.60041863 | 0.933464255 |
| 0.278006945 | 0.523787527 | 0.60042633 | 0.933464255 |
| 2.667437693 | -0.523780767 | 0.600431032 | 0.933464255 |
| 0.365986045 | -0.523777971 | 0.600432977 | 0.933464255 |
| 0.365986045 | -0.523777971 | 0.600432977 | 0.933464255 |
| 0.365986045 | -0.523777971 | 0.600432977 | 0.933464255 |
| 0.365986045 | -0.523777971 | 0.600432977 | 0.933464255 |
| 0.337637969 | 0.523741552 | 0.600458311 | 0.933464255 |
| 0.2658397 | -0.523668998 | 0.600508782 | 0.933464255 |
| 3.239318386 | -0.523654589 | 0.600518806 | 0.933464255 |
| 0.261426256 | -0.523633145 | 0.600533724 | 0.933464255 |
| 0.452203041 | 0.523627517 | 0.600537639 | 0.933464255 |
| 0.562567581 | -0.523616099 | 0.600545582 | 0.933464255 |
| 0.49142056 | 0.523604014 | 0.600553989 | 0.933464255 |
| 0.200452189 | -0.5235128 | 0.600617446 | 0.933464255 |
| 0.110126711 | 0.523505838 | 0.600622289 | 0.933464255 |
| 0.232017717 | -0.523497846 | 0.60062785 | 0.933464255 |
| 0.452740838 | -0.523496741 | 0.600628618 | 0.933464255 |
| 1.601281716 | 0.523373849 | 0.600714119 | 0.933541305 |
| 0.468434244 | 0.523352903 | 0.600728692 | 0.933541305 |
| 3.235141115 | 0.523287758 | 0.600774019 | 0.933541305 |
| 0.343526305 | 0.523284384 | 0.600776366 | 0.933541305 |
| 1.206036667 | 0.523260478 | 0.600793 | 0.933541305 |
| 0.126516352 | -0.523114135 | 0.60089483 | 0.933562044 |
| 0.510592137 | -0.523105652 | 0.600900732 | 0.933562044 |
| 3.238257852 | -0.523094708 | 0.600908348 | 0.933562044 |
| 0.1221655 | 0.523048463 | 0.600940529 | 0.933562044 |
| 0.526050626 | 0.523031153 | 0.600952574 | 0.933562044 |
| 1.583821886 | -0.523027171 | 0.600955345 | 0.933562044 |
| 0.385598846 | 0.523010313 | 0.600967076 | 0.933562044 |
| 3.232721587 | -0.522924738 | 0.601026629 | 0.933618884 |
| 0.737673441 | -0.522843401 | 0.601083234 | 0.933627294 |
| 3.232408654 | 0.522795977 | 0.60111624 | 0.933627294 |
| 1.087072489 | 0.522777217 | 0.601129296 | 0.933627294 |
| 0.188446003 | -0.522703635 | 0.601180509 | 0.933627294 |
| 0.519926344 | -0.522671154 | 0.601203116 | 0.933627294 |
| 1.54616896 | -0.522643334 | 0.601222479 | 0.933627294 |
| 0.071078551 | 0.522610915 | 0.601245043 | 0.933627294 |
| 0.066692048 | -0.522592403 | 0.601257929 | 0.933627294 |
| 1.651427193 | -0.522577758 | 0.601268122 | 0.933627294 |
| 0.121895154 | -0.522514643 | 0.601312054 | 0.933627294 |
| 0.674133989 | -0.522473834 | 0.60134046 | 0.933627294 |
| 0.084968759 | 0.522471499 | 0.601342086 | 0.933627294 |
| 0.107926823 | -0.522460863 | 0.601349489 | 0.933627294 |
| 0.417110716 | -0.522443762 | 0.601361393 | 0.933627294 |

| | | | |
| --- | --- | --- | --- |
| 0.495118059 | -0.522374568 | 0.60140956 | 0.933627294 |
| 0.339466297 | 0.522358889 | 0.601420474 | 0.933627294 |
| 2.675303938 | -0.522356105 | 0.601422413 | 0.933627294 |
| 1.084435082 | 0.522253675 | 0.601493718 | 0.93364628 |
| 0.151758317 | 0.522187117 | 0.601540055 | 0.93364628 |
| 3.233391394 | 0.522185051 | 0.601541494 | 0.93364628 |
| 0.088891905 | -0.522156649 | 0.601561267 | 0.93364628 |
| 1.687520315 | 0.522120018 | 0.601586769 | 0.93364628 |
| 0.892160969 | -0.522100252 | 0.601600531 | 0.93364628 |
| 0.284337957 | -0.522094655 | 0.601604428 | 0.93364628 |
| 2.05880271 | -0.522074657 | 0.601618351 | 0.93364628 |
| 0.18048643 | -0.521923261 | 0.601723762 | 0.933769295 |
| 2.069749768 | -0.521854191 | 0.601771855 | 0.933769295 |
| 0.678380708 | 0.521846044 | 0.601777528 | 0.933769295 |
| 0.622502442 | 0.521828874 | 0.601789484 | 0.933769295 |
| 0.346509477 | 0.521707105 | 0.601874277 | 0.933834942 |
| 0.381361786 | -0.521699388 | 0.601879651 | 0.933834942 |
| 2.611701931 | 0.521657152 | 0.601909063 | 0.933834942 |
| 0.492718551 | 0.521623963 | 0.601932176 | 0.933834942 |
| 0.581817742 | -0.521603204 | 0.601946632 | 0.933834942 |
| 0.256832916 | 0.521506518 | 0.602013966 | 0.933882767 |
| 1.551452189 | 0.521492975 | 0.602023398 | 0.933882767 |
| 0.528948297 | 0.521430341 | 0.60206702 | 0.933887978 |
| 0.168012009 | -0.521422191 | 0.602072696 | 0.933887978 |
| 0.312212381 | -0.521369983 | 0.602109058 | 0.93390875 |
| 0.263524808 | -0.52127693 | 0.60217387 | 0.933935495 |
| 2.210517243 | -0.521251148 | 0.602191827 | 0.933935495 |
| 0.197477547 | -0.521089632 | 0.602304333 | 0.933935495 |
| 0.63605597 | -0.521073146 | 0.602315817 | 0.933935495 |
| 0.55847334 | -0.521013786 | 0.602357168 | 0.933935495 |
| 3.229551023 | -0.520978229 | 0.602381938 | 0.933935495 |
| 2.694757346 | 0.520892021 | 0.602441994 | 0.933935495 |
| 0.518402527 | -0.520865848 | 0.602460228 | 0.933935495 |
| 0.110777697 | -0.520842993 | 0.60247615 | 0.933935495 |
| 1.997395763 | 0.520813261 | 0.602496864 | 0.933935495 |
| 0.627333244 | 0.520800002 | 0.602506101 | 0.933935495 |
| 0.169752603 | 0.520791643 | 0.602511925 | 0.933935495 |
| 1.174475137 | -0.520773857 | 0.602524317 | 0.933935495 |
| 0.134592347 | 0.520719464 | 0.602562214 | 0.933935495 |
| 2.083329024 | 0.520687554 | 0.602584446 | 0.933935495 |
| 2.083329024 | 0.520687554 | 0.602584446 | 0.933935495 |
| 2.079486288 | -0.520684497 | 0.602586576 | 0.933935495 |
| 2.125357433 | -0.520663526 | 0.602601187 | 0.933935495 |
| 1.146280191 | -0.520630728 | 0.602624039 | 0.933935495 |
| 1.59214338 | 0.520607467 | 0.602640247 | 0.933935495 |

| | | | |
|---|---|---|---|
| 0.260969947 | 0.520596697 | 0.602647751 | 0.933935495 |
| 1.614528026 | -0.520573231 | 0.602664101 | 0.933935495 |
| 0.142781976 | 0.520527438 | 0.602696009 | 0.933935495 |
| 0.251823252 | 0.520524847 | 0.602697815 | 0.933935495 |
| 0.433754993 | 0.520520901 | 0.602700564 | 0.933935495 |
| 1.653643324 | -0.520432188 | 0.602762381 | 0.933982092 |
| 0.395848797 | -0.520377153 | 0.602800731 | 0.933982092 |
| 0.296622686 | 0.520328655 | 0.602834527 | 0.933982092 |
| 1.545460551 | -0.52032674 | 0.602835862 | 0.933982092 |
| 0.414372862 | -0.520280021 | 0.602868419 | 0.933982092 |
| 0.55963689 | -0.520279955 | 0.602868465 | 0.933982092 |
| 2.117285854 | 0.520114814 | 0.602983554 | 0.934093887 |
| 0.143981977 | 0.520097468 | 0.602995643 | 0.934093887 |
| 3.23639093 | -0.520077515 | 0.603009549 | 0.934093887 |
| 1.113339671 | 0.520017981 | 0.603051042 | 0.934111899 |
| 0.335495287 | -0.519970011 | 0.603084477 | 0.934111899 |
| 1.644097996 | -0.519961941 | 0.603090102 | 0.934111899 |
| 2.104813768 | -0.519690346 | 0.603279417 | 0.934299775 |
| 0.574060721 | -0.519659372 | 0.603301009 | 0.934299775 |
| 0.416002455 | -0.519623239 | 0.603326197 | 0.934299775 |
| 2.635126064 | -0.519567621 | 0.603364971 | 0.934299775 |
| 0.182847819 | -0.51955122 | 0.603376404 | 0.934299775 |
| 0.35622585 | -0.519545563 | 0.603380348 | 0.934299775 |
| 0.168808695 | -0.51950883 | 0.603405957 | 0.934299775 |
| 0.068400554 | 0.519463712 | 0.603437412 | 0.934299775 |
| 2.082537506 | -0.519459 | 0.603440697 | 0.934299775 |
| 0.452207427 | -0.519433527 | 0.603458457 | 0.934299775 |
| 3.236066765 | -0.519425326 | 0.603464174 | 0.934299775 |
| 2.660655524 | -0.519315363 | 0.603540842 | 0.934371042 |
| 0.199036352 | -0.519293382 | 0.603556168 | 0.934371042 |
| 0.263125441 | 0.519234716 | 0.603597073 | 0.934398789 |
| 0.484727754 | 0.519156812 | 0.603651393 | 0.934426142 |
| 0.316497377 | 0.519143454 | 0.603660708 | 0.934426142 |
| 2.238993169 | 0.518895032 | 0.603833942 | 0.934594113 |
| 0.252368154 | 0.518880713 | 0.603843928 | 0.934594113 |
| 1.660001791 | -0.518877064 | 0.603846473 | 0.934594113 |
| 0.206837769 | 0.518827202 | 0.603881247 | 0.934594113 |
| 0.104345621 | 0.518773945 | 0.60391839 | 0.934594113 |
| 2.088056283 | -0.51874261 | 0.603940243 | 0.934594113 |
| 3.243816089 | -0.518688959 | 0.603977662 | 0.934594113 |
| 0.512652976 | 0.518688695 | 0.603977847 | 0.934594113 |
| 0.415219931 | 0.518585529 | 0.604049803 | 0.934594113 |
| 0.08447565 | 0.518574638 | 0.604057399 | 0.934594113 |
| 2.637999177 | 0.51840743 | 0.604174032 | 0.934594113 |
| 0.672533881 | -0.518405987 | 0.604175038 | 0.934594113 |

| | | | |
|---|---|---|---|
| 0.427648291 | -0.518354905 | 0.604210672 | 0.934594113 |
| 1.357764979 | 0.51834938 | 0.604214526 | 0.934594113 |
| 3.23183368 | -0.518291648 | 0.604254799 | 0.934594113 |
| 1.576112593 | -0.518270088 | 0.60426984 | 0.934594113 |
| 1.015064913 | 0.518247515 | 0.604285587 | 0.934594113 |
| 0.208686963 | 0.518238534 | 0.604291852 | 0.934594113 |
| 0.563301423 | -0.518236688 | 0.60429314 | 0.934594113 |
| 0.094385281 | -0.518235725 | 0.604293812 | 0.934594113 |
| 1.552589184 | 0.518203528 | 0.604316274 | 0.934594113 |
| 0.103702823 | 0.518196967 | 0.604320851 | 0.934594113 |
| 0.650016659 | -0.518137524 | 0.604362321 | 0.934594113 |
| 2.126680823 | 0.518122064 | 0.604373107 | 0.934594113 |
| 0.741465801 | 0.518093785 | 0.604392836 | 0.934594113 |
| 0.970652732 | -0.518075441 | 0.604405635 | 0.934594113 |
| 1.085413222 | 0.518065713 | 0.604412422 | 0.934594113 |
| 0.386593224 | 0.5180651 | 0.604412849 | 0.934594113 |
| 1.64388261 | 0.518017604 | 0.604445987 | 0.934609809 |
| 3.236896541 | -0.5179056 | 0.604524135 | 0.934675511 |
| 0.075973375 | -0.517890807 | 0.604534456 | 0.934675511 |
| 0.89361511 | 0.517607468 | 0.60473217 | 0.934922374 |
| 0.379274636 | 0.517596086 | 0.604740113 | 0.934922374 |
| 1.557715841 | -0.517539397 | 0.604779675 | 0.934937706 |
| 0.100253714 | -0.517476501 | 0.604823569 | 0.934937706 |
| 0.219554502 | -0.517436182 | 0.604851707 | 0.934937706 |
| 0.513143549 | -0.517387439 | 0.604885726 | 0.934937706 |
| 2.625440155 | -0.51735733 | 0.604906741 | 0.934937706 |
| 0.371028585 | 0.517347084 | 0.604913892 | 0.934937706 |
| 0.126384495 | 0.517344688 | 0.604915564 | 0.934937706 |
| 0.259252616 | -0.517318285 | 0.604933992 | 0.934937706 |
| 3.236407728 | -0.517240564 | 0.604988239 | 0.934951451 |
| 0.72605692 | -0.517238473 | 0.604989698 | 0.934951451 |
| 2.605751528 | -0.517183487 | 0.605028078 | 0.934951451 |
| 3.237388345 | -0.517131721 | 0.605064211 | 0.934951451 |
| 0.161391942 | -0.517101613 | 0.605085228 | 0.934951451 |
| 0.339651766 | -0.516935587 | 0.605201125 | 0.934951451 |
| 0.297244163 | -0.516932233 | 0.605203466 | 0.934951451 |
| 1.067920408 | 0.516888597 | 0.605233928 | 0.934951451 |
| 2.64356377 | -0.516868638 | 0.605247862 | 0.934951451 |
| 0.411613134 | 0.516868373 | 0.605248047 | 0.934951451 |
| 2.6931154 | -0.516820135 | 0.605281723 | 0.934951451 |
| 0.494139884 | -0.516751177 | 0.605329866 | 0.934951451 |
| 0.46148704 | -0.516710696 | 0.605358129 | 0.934951451 |
| 1.205677016 | -0.516619394 | 0.605421874 | 0.934951451 |
| 0.48763536 | -0.516609177 | 0.605429008 | 0.934951451 |
| 0.105482095 | -0.516535551 | 0.605480416 | 0.934951451 |

| | | | |
|---|---|---|---|
| 0.176507604 | 0.516510797 | 0.6054977 | 0.934951451 |
| 0.520968919 | -0.516505882 | 0.605501132 | 0.934951451 |
| 0.179322046 | -0.516496235 | 0.605507868 | 0.934951451 |
| 1.624819858 | 0.516391855 | 0.605580754 | 0.934951451 |
| 0.363713081 | -0.516389327 | 0.605582519 | 0.934951451 |
| 3.228689199 | 0.516357377 | 0.605604829 | 0.934951451 |
| 0.169671903 | -0.516292381 | 0.605650217 | 0.934951451 |
| 2.058309708 | 0.516288664 | 0.605652812 | 0.934951451 |
| 0.469176988 | 0.516281697 | 0.605657677 | 0.934951451 |
| 1.583526888 | 0.516258941 | 0.605673569 | 0.934951451 |
| 0.154764431 | -0.516188834 | 0.605722528 | 0.934951451 |
| 2.111103421 | -0.516150663 | 0.605749185 | 0.934951451 |
| 0.316454382 | 0.516147175 | 0.605751622 | 0.934951451 |
| 3.23000916 | 0.516118969 | 0.60577132 | 0.934951451 |
| 0.194594921 | -0.516082546 | 0.605796758 | 0.934951451 |
| 0.526446419 | -0.516052862 | 0.605817489 | 0.934951451 |
| 0.088516399 | 0.516040927 | 0.605825825 | 0.934951451 |
| 3.237070696 | 0.51595079 | 0.605888779 | 0.934951451 |
| 0.268711924 | 0.51587644 | 0.60594071 | 0.934951451 |
| 2.713521776 | -0.515855647 | 0.605955234 | 0.934951451 |
| 0.121459817 | 0.515851805 | 0.605957917 | 0.934951451 |
| 1.603063061 | 0.515808702 | 0.605988024 | 0.934951451 |
| 3.241771892 | -0.515807838 | 0.605988628 | 0.934951451 |
| 1.175419275 | 0.51580666 | 0.605989451 | 0.934951451 |
| 0.69779865 | 0.515792663 | 0.605999227 | 0.934951451 |
| 0.387436218 | 0.515732458 | 0.606041282 | 0.934951451 |
| 0.339406532 | 0.515703617 | 0.606061428 | 0.934951451 |
| 0.845039464 | -0.515636496 | 0.606108316 | 0.934951451 |
| 3.230154868 | -0.515629339 | 0.606113315 | 0.934951451 |
| 0.193361534 | 0.515621212 | 0.606118993 | 0.934951451 |
| 0.269149614 | -0.515564067 | 0.606158912 | 0.934951451 |
| 3.238470558 | -0.51555897 | 0.606162473 | 0.934951451 |
| 0.348315928 | 0.515551561 | 0.606167649 | 0.934951451 |
| 0.177935093 | 0.515475389 | 0.606220863 | 0.934951451 |
| 0.17556895 | 0.515462654 | 0.60622976 | 0.934951451 |
| 0.308686314 | 0.515403673 | 0.606270966 | 0.934951451 |
| 1.573697355 | -0.51536983 | 0.606294611 | 0.934951451 |
| 0.517133153 | 0.515337255 | 0.60631737 | 0.934951451 |
| 2.060705626 | 0.51533516 | 0.606318834 | 0.934951451 |
| 0.728619861 | -0.515274936 | 0.606360911 | 0.934951451 |
| 0.104679346 | -0.515213615 | 0.606403756 | 0.934951451 |
| 1.699570753 | 0.515161323 | 0.606440294 | 0.934951451 |
| 3.23277698 | 0.515142939 | 0.606453139 | 0.934951451 |
| 0.578918823 | -0.515132497 | 0.606460436 | 0.934951451 |
| 3.233019425 | -0.515015682 | 0.606542062 | 0.934951451 |

| | | | |
|---|---|---|---|
| 0.335032393 | 0.514970721 | 0.60657348 | 0.934951451 |
| 0.283989539 | 0.514927017 | 0.606604021 | 0.934951451 |
| 0.092479953 | -0.514892977 | 0.606627809 | 0.934951451 |
| 0.087344902 | -0.514828605 | 0.606672794 | 0.934951451 |
| 0.213310087 | -0.514811835 | 0.606684515 | 0.934951451 |
| 1.163703966 | 0.514781876 | 0.606705452 | 0.934951451 |
| 0.633510061 | -0.514773694 | 0.60671117 | 0.934951451 |
| 0.633510061 | -0.514773694 | 0.60671117 | 0.934951451 |
| 0.633510061 | -0.514773694 | 0.60671117 | 0.934951451 |
| 0.633510061 | -0.514773694 | 0.60671117 | 0.934951451 |
| 0.813486196 | -0.514760882 | 0.606720124 | 0.934951451 |
| 0.353133848 | 0.514742141 | 0.606733221 | 0.934951451 |
| 3.232225232 | 0.514693399 | 0.606767287 | 0.934951451 |
| 0.181862983 | 0.514606808 | 0.606827807 | 0.934951451 |
| 2.683124597 | 0.514590542 | 0.606839176 | 0.934951451 |
| 1.384035244 | -0.514575822 | 0.606849464 | 0.934951451 |
| 0.239820713 | 0.514575015 | 0.606850028 | 0.934951451 |
| 0.189790373 | 0.514548445 | 0.606868599 | 0.934951451 |
| 0.411585206 | 0.51451724 | 0.60689041 | 0.934951451 |
| 0.549372371 | -0.514410533 | 0.606964997 | 0.934951451 |
| 0.176529365 | -0.514409642 | 0.606965619 | 0.934951451 |
| 0.349638943 | -0.514395244 | 0.606975683 | 0.934951451 |
| 0.228046696 | -0.514364978 | 0.60699684 | 0.934951451 |
| 3.23241581 | 0.514342835 | 0.607012319 | 0.934951451 |
| 0.368434092 | -0.514333991 | 0.607018501 | 0.934951451 |
| 3.239224978 | 0.514291041 | 0.607048525 | 0.934951451 |
| 0.219601213 | -0.514269661 | 0.60706347 | 0.934951451 |
| 0.604769048 | 0.514226047 | 0.607093959 | 0.934951451 |
| 2.016602694 | 0.51422216 | 0.607096677 | 0.934951451 |
| 1.633856046 | 0.514154539 | 0.607143949 | 0.934951451 |
| 2.677338677 | -0.51413358 | 0.607158602 | 0.934951451 |
| 0.195245024 | -0.514071082 | 0.607202295 | 0.934951451 |
| 1.406663066 | 0.514037149 | 0.607226018 | 0.934951451 |
| 1.600469663 | -0.514033569 | 0.607228521 | 0.934951451 |
| 0.452339351 | 0.513951651 | 0.607285794 | 0.934951451 |
| 0.077240678 | 0.513896089 | 0.607324642 | 0.934951451 |
| 1.594312099 | 0.513891201 | 0.60732806 | 0.934951451 |
| 0.221611857 | -0.513815998 | 0.607380642 | 0.934951451 |
| 0.380455208 | -0.51381087 | 0.607384228 | 0.934951451 |
| 0.269752021 | 0.513769858 | 0.607412904 | 0.934951451 |
| 1.550889113 | 0.513699671 | 0.607461982 | 0.934951451 |
| 1.653501806 | -0.513684603 | 0.607472519 | 0.934951451 |
| 0.455848791 | -0.513670592 | 0.607482316 | 0.934951451 |
| 3.233562913 | 0.51363791 | 0.60750517 | 0.934951451 |
| 0.330151721 | 0.513597527 | 0.607533409 | 0.934951451 |

| | | | |
|---|---|---|---|
| 0.226150185 | 0.51359654 | 0.607534099 | 0.934951451 |
| 0.188580365 | -0.513526889 | 0.607582807 | 0.934951451 |
| 0.618756279 | 0.513501678 | 0.607600437 | 0.934951451 |
| 0.640585576 | -0.51349088 | 0.607607989 | 0.934951451 |
| 1.098455508 | 0.513435656 | 0.607646609 | 0.934951451 |
| 0.190330484 | -0.513426592 | 0.607652948 | 0.934951451 |
| 0.348826703 | 0.513408804 | 0.607665388 | 0.934951451 |
| 3.245229047 | -0.513384971 | 0.607682056 | 0.934951451 |
| 1.616230927 | 0.513359287 | 0.607700019 | 0.934951451 |
| 0.312031265 | 0.513290495 | 0.607748132 | 0.934951451 |
| 1.658043058 | -0.513279931 | 0.607755521 | 0.934951451 |
| 0.481064883 | -0.513183558 | 0.607822926 | 0.934951451 |
| 3.237616312 | 0.513164918 | 0.607835964 | 0.934951451 |
| 0.379923615 | -0.51315651 | 0.607841845 | 0.934951451 |
| 0.289067112 | -0.513143444 | 0.607850984 | 0.934951451 |
| 0.108025322 | -0.513065098 | 0.607905785 | 0.934951451 |
| 1.227241764 | -0.513052534 | 0.607914573 | 0.934951451 |
| 0.469900293 | -0.51302189 | 0.607936009 | 0.934951451 |
| 0.062570036 | 0.513021512 | 0.607936273 | 0.934951451 |
| 2.665435003 | -0.51298772 | 0.60795991 | 0.934951451 |
| 0.384866337 | -0.512967351 | 0.607974159 | 0.934951451 |
| 1.179496767 | 0.512944605 | 0.607990071 | 0.934951451 |
| 1.599020317 | 0.512938179 | 0.607994566 | 0.934951451 |
| 0.414416713 | 0.512883888 | 0.608032544 | 0.934951451 |
| 3.234908424 | -0.512868037 | 0.608043633 | 0.934951451 |
| 0.209561638 | 0.512847483 | 0.608058012 | 0.934951451 |
| 0.218313601 | 0.512806782 | 0.608086486 | 0.934951451 |
| 0.141882083 | -0.512801464 | 0.608090206 | 0.934951451 |
| 3.233999344 | -0.512620202 | 0.608217019 | 0.934951451 |
| 0.87293854 | -0.512580694 | 0.608244661 | 0.934951451 |
| 0.228796869 | -0.512561224 | 0.608258283 | 0.934951451 |
| 0.228796869 | -0.512561224 | 0.608258283 | 0.934951451 |
| 1.668278126 | 0.512487736 | 0.608309702 | 0.934951451 |
| 0.144282873 | 0.512464221 | 0.608326155 | 0.934951451 |
| 0.852066727 | -0.512438658 | 0.608344041 | 0.934951451 |
| 2.673686028 | 0.512406507 | 0.608366538 | 0.934951451 |
| 0.119424026 | 0.51238636 | 0.608380636 | 0.934951451 |
| 1.603135487 | -0.512309193 | 0.608434632 | 0.934951451 |
| 2.084457031 | -0.512294619 | 0.60844483 | 0.934951451 |
| 0.14533407 | 0.51225353 | 0.608473583 | 0.934951451 |
| 0.681725402 | -0.512198293 | 0.608512238 | 0.934951451 |
| 2.14844032 | -0.512089426 | 0.608588425 | 0.934951451 |
| 0.16866642 | 0.512040369 | 0.608622757 | 0.934951451 |
| 0.416568615 | -0.512001542 | 0.60864993 | 0.934951451 |
| 0.581736213 | -0.511997592 | 0.608652695 | 0.934951451 |

| | | | |
| --- | --- | --- | --- |
| 0.57513191 | -0.511997523 | 0.608652743 | 0.934951451 |
| 1.546433441 | 0.511982255 | 0.608663429 | 0.934951451 |
| 2.666119444 | -0.511943858 | 0.608690302 | 0.934951451 |
| 0.403633982 | -0.511904073 | 0.608718147 | 0.934951451 |
| 2.036498622 | 0.511899075 | 0.608721646 | 0.934951451 |
| 0.49423193 | -0.511807703 | 0.608785599 | 0.934951451 |
| 2.029032085 | -0.511791032 | 0.608797267 | 0.934951451 |
| 2.130586154 | 0.511767108 | 0.608814013 | 0.934951451 |
| 1.633935488 | -0.511747501 | 0.608827737 | 0.934951451 |
| 0.451779927 | 0.511741515 | 0.608831927 | 0.934951451 |
| 0.703716195 | -0.511660286 | 0.608888785 | 0.934951451 |
| 0.75166366 | 0.51163468 | 0.608906709 | 0.934951451 |
| 1.098418136 | -0.5116315 | 0.608908935 | 0.934951451 |
| 0.190494436 | -0.511583665 | 0.60894242 | 0.934951451 |
| 3.231874302 | -0.511536716 | 0.608975286 | 0.934951451 |
| 0.156161132 | -0.511498634 | 0.609001944 | 0.934951451 |
| 0.352033249 | -0.511467807 | 0.609023525 | 0.934951451 |
| 0.315699855 | -0.511447158 | 0.609037981 | 0.934951451 |
| 0.145243094 | -0.511429259 | 0.609050511 | 0.934951451 |
| 0.118416615 | 0.511408744 | 0.609064874 | 0.934951451 |
| 0.117808835 | 0.5113541 | 0.609103129 | 0.934951451 |
| 1.050368104 | -0.511213713 | 0.609201418 | 0.934951451 |
| 0.235568797 | -0.511174119 | 0.609229139 | 0.934951451 |
| 2.047872631 | -0.511125231 | 0.609263369 | 0.934951451 |
| 0.392650125 | -0.51108959 | 0.609288325 | 0.934951451 |
| 1.138824243 | -0.511084535 | 0.609291865 | 0.934951451 |
| 1.065647638 | 0.51104367 | 0.609320478 | 0.934951451 |
| 1.123526231 | 0.511024613 | 0.609333822 | 0.934951451 |
| 0.279895154 | 0.510974914 | 0.609368623 | 0.934951451 |
| 0.703267382 | -0.510960919 | 0.609378423 | 0.934951451 |
| 2.073812791 | 0.510954641 | 0.609382819 | 0.934951451 |
| 0.302714424 | -0.510953402 | 0.609383686 | 0.934951451 |
| 1.096577543 | -0.510934008 | 0.609397267 | 0.934951451 |
| 0.552324019 | -0.510872969 | 0.60944001 | 0.934951451 |
| 1.321642604 | -0.51086485 | 0.609445696 | 0.934951451 |
| 0.920862038 | 0.510855487 | 0.609452252 | 0.934951451 |
| 1.314433168 | 0.510836606 | 0.609465474 | 0.934951451 |
| 0.779584566 | 0.51073112 | 0.609539347 | 0.934951451 |
| 0.200968121 | -0.510661717 | 0.609587952 | 0.934951451 |
| 1.25239203 | 0.51065783 | 0.609590674 | 0.934951451 |
| 1.00466282 | 0.510606222 | 0.609626818 | 0.934951451 |
| 0.611614711 | 0.510605448 | 0.60962736 | 0.934951451 |
| 1.000354845 | -0.510529164 | 0.609680788 | 0.934951451 |
| 0.125011813 | -0.510524422 | 0.60968411 | 0.934951451 |
| 3.228950307 | 0.510457592 | 0.609730917 | 0.934951451 |

| | | | |
|---|---|---|---|
| 1.585400073 | 0.510443229 | 0.609740978 | 0.934951451 |
| 2.605286467 | 0.510442368 | 0.609741581 | 0.934951451 |
| 3.228823933 | 0.510399516 | 0.609771596 | 0.934951451 |
| 0.194035827 | 0.51028636 | 0.609850857 | 0.934951451 |
| 1.119830122 | -0.510274838 | 0.609858928 | 0.934951451 |
| 1.69325359 | -0.51018159 | 0.609924249 | 0.934951451 |
| 0.196085718 | 0.5101791 | 0.609925993 | 0.934951451 |
| 0.29726298 | -0.510169733 | 0.609932555 | 0.934951451 |
| 0.755479959 | -0.510096991 | 0.609983513 | 0.934951451 |
| 0.256960174 | 0.510091287 | 0.609987509 | 0.934951451 |
| 0.219472399 | -0.51002592 | 0.610033303 | 0.934951451 |
| 0.371403389 | -0.510010143 | 0.610044355 | 0.934951451 |
| 0.115342905 | 0.509991599 | 0.610057347 | 0.934951451 |
| 0.514685901 | 0.509991007 | 0.610057762 | 0.934951451 |
| 1.558681129 | 0.509968136 | 0.610073785 | 0.934951451 |
| 0.267394265 | -0.509959295 | 0.610079979 | 0.934951451 |
| 0.149960148 | -0.509943109 | 0.61009132 | 0.934951451 |
| 2.003711085 | -0.5099427 | 0.610091606 | 0.934951451 |
| 0.725984063 | -0.509929427 | 0.610100905 | 0.934951451 |
| 2.05084218 | -0.509896916 | 0.610123683 | 0.934951451 |
| 0.818513369 | -0.509874102 | 0.610139667 | 0.934951451 |
| 0.294727522 | -0.509833325 | 0.610168237 | 0.934951451 |
| 0.254955392 | 0.509786257 | 0.610201215 | 0.934951451 |
| 1.156205716 | -0.509778136 | 0.610206905 | 0.934951451 |
| 0.479902556 | 0.509766 | 0.610215408 | 0.934951451 |
| 0.248639152 | -0.509739606 | 0.610233901 | 0.934951451 |
| 0.159920862 | -0.509738301 | 0.610234816 | 0.934951451 |
| 0.224117534 | 0.509723566 | 0.61024514 | 0.934951451 |
| 0.720685087 | -0.509704345 | 0.610258608 | 0.934951451 |
| 0.135413201 | -0.509627512 | 0.610312446 | 0.934951451 |
| 0.138589371 | 0.509582675 | 0.610343864 | 0.934951451 |
| 2.030694126 | -0.509580529 | 0.610345368 | 0.934951451 |
| 0.245783937 | 0.50952063 | 0.610387342 | 0.934951451 |
| 0.304199273 | 0.509516517 | 0.610390224 | 0.934951451 |
| 0.270890006 | -0.509492604 | 0.610406981 | 0.934951451 |
| 0.599223953 | -0.509421982 | 0.610456471 | 0.934951451 |
| 0.389328051 | 0.509419485 | 0.610458221 | 0.934951451 |
| 3.23159443 | -0.509415099 | 0.610461295 | 0.934951451 |
| 2.619749001 | -0.509389925 | 0.610478937 | 0.934951451 |
| 0.600534942 | -0.509368033 | 0.610494279 | 0.934951451 |
| 0.147204951 | 0.5093193 | 0.610528432 | 0.934951451 |
| 0.48172257 | 0.509292889 | 0.610546942 | 0.934951451 |
| 2.080861635 | -0.509246927 | 0.610579154 | 0.934951451 |
| 0.073492718 | 0.509235947 | 0.610586849 | 0.934951451 |
| 3.243633128 | -0.509130002 | 0.610661103 | 0.934951451 |

| | | | |
| --- | --- | --- | --- |
| 3.23255436 | -0.509125579 | 0.610664203 | 0.934951451 |
| 0.529146608 | -0.509118226 | 0.610669357 | 0.934951451 |
| 0.247494201 | 0.509049012 | 0.61071787 | 0.934951451 |
| 0.22865983 | 0.509013469 | 0.610742783 | 0.934951451 |
| 3.237363173 | 0.509008246 | 0.610746444 | 0.934951451 |
| 0.543634544 | 0.508949001 | 0.610787972 | 0.934951451 |
| 2.161746824 | 0.508923594 | 0.610805781 | 0.934951451 |
| 0.385651167 | 0.508894116 | 0.610826445 | 0.934951451 |
| 0.841807669 | -0.508878895 | 0.610837114 | 0.934951451 |
| 0.729687125 | -0.508877659 | 0.61083798 | 0.934951451 |
| 0.778009449 | -0.50886206 | 0.610848915 | 0.934951451 |
| 1.062109417 | -0.508854232 | 0.610854403 | 0.934951451 |
| 0.299192895 | 0.50884592 | 0.610860229 | 0.934951451 |
| 1.509669455 | -0.508842127 | 0.610862888 | 0.934951451 |
| 3.236608828 | -0.508836166 | 0.610867067 | 0.934951451 |
| 3.239609836 | -0.508756232 | 0.610923102 | 0.934951451 |
| 0.192781356 | -0.508619176 | 0.611019185 | 0.934951451 |
| 1.53859272 | -0.508574136 | 0.611050762 | 0.934951451 |
| 2.556755302 | 0.50847076 | 0.61112324 | 0.934951451 |
| 0.48624991 | 0.508285672 | 0.611253017 | 0.934951451 |
| 0.21124092 | -0.508148737 | 0.611349038 | 0.934951451 |
| 0.150533255 | 0.508071222 | 0.611403396 | 0.934951451 |
| 0.160755489 | 0.508067116 | 0.611406276 | 0.934951451 |
| 1.928227731 | -0.507978923 | 0.611468125 | 0.934951451 |
| 2.653226151 | 0.507974675 | 0.611471104 | 0.934951451 |
| 0.133055021 | 0.507938125 | 0.611496737 | 0.934951451 |
| 1.23253191 | -0.507925325 | 0.611505714 | 0.934951451 |
| 2.015229694 | -0.507917902 | 0.611510919 | 0.934951451 |
| 0.17400456 | -0.507905016 | 0.611519957 | 0.934951451 |
| 3.24037423 | -0.50790439 | 0.611520396 | 0.934951451 |
| 0.545819574 | -0.507885447 | 0.611533681 | 0.934951451 |
| 2.098073641 | -0.507882867 | 0.611535491 | 0.934951451 |
| 0.502361719 | -0.507859104 | 0.611552157 | 0.934951451 |
| 1.136514595 | -0.507851047 | 0.611557808 | 0.934951451 |
| 0.565390503 | -0.507850389 | 0.611558269 | 0.934951451 |
| 1.119731064 | -0.507849974 | 0.61155856 | 0.934951451 |
| 1.145470923 | 0.50775015 | 0.611628574 | 0.934951451 |
| 3.232826753 | -0.507746362 | 0.61163123 | 0.934951451 |
| 1.638293572 | -0.507684617 | 0.611674538 | 0.934951451 |
| 3.234697062 | -0.507677728 | 0.61167937 | 0.934951451 |
| 0.440177018 | 0.507623131 | 0.611717666 | 0.934951451 |
| 0.269511649 | 0.507618811 | 0.611720696 | 0.934951451 |
| 0.502868332 | 0.507613272 | 0.611724581 | 0.934951451 |
| 1.099365465 | -0.507562546 | 0.611760162 | 0.934951451 |
| 2.14666433 | -0.507546732 | 0.611771255 | 0.934951451 |

| | | | |
|---|---|---|---|
| 0.106892482 | 0.507480036 | 0.61181804 | 0.934951451 |
| 2.684733072 | 0.507437268 | 0.611848042 | 0.934951451 |
| 0.627061253 | -0.507419896 | 0.611860229 | 0.934951451 |
| 1.068155855 | -0.507386139 | 0.611883909 | 0.934951451 |
| 0.140241148 | -0.507369667 | 0.611895465 | 0.934951451 |
| 0.153018537 | -0.50727612 | 0.611961092 | 0.934951451 |
| 1.11648498 | 0.507273657 | 0.61196282 | 0.934951451 |
| 0.22377574 | 0.507272101 | 0.611963911 | 0.934951451 |
| 0.157406777 | -0.507220051 | 0.612000427 | 0.934951451 |
| 0.384924547 | -0.507177264 | 0.612030446 | 0.934951451 |
| 1.058125176 | -0.507160114 | 0.612042479 | 0.934951451 |
| 3.229006709 | -0.507152479 | 0.612047835 | 0.934951451 |
| 0.195631292 | 0.507130334 | 0.612063372 | 0.934951451 |
| 3.238901072 | -0.50707402 | 0.612102883 | 0.934951451 |
| 0.686222276 | 0.507049591 | 0.612120023 | 0.934951451 |
| 0.199318749 | -0.507010693 | 0.612147316 | 0.934951451 |
| 0.197462266 | -0.507008839 | 0.612148617 | 0.934951451 |
| 3.237346118 | -0.506971514 | 0.612174806 | 0.934951451 |
| 0.260161014 | 0.506965006 | 0.612179372 | 0.934951451 |
| 1.570837404 | -0.506936028 | 0.612199705 | 0.934951451 |
| 0.073593705 | -0.506856036 | 0.612255835 | 0.934951451 |
| 1.090171882 | -0.506844731 | 0.612263768 | 0.934951451 |
| 2.154388355 | 0.50683704 | 0.612269165 | 0.934951451 |
| 0.296325727 | 0.506829669 | 0.612274337 | 0.934951451 |
| 2.035677102 | 0.50678136 | 0.612308236 | 0.934951451 |
| 0.078118456 | -0.506760864 | 0.61232262 | 0.934951451 |
| 1.541028071 | -0.506743543 | 0.612334774 | 0.934951451 |
| 0.098120295 | 0.506730539 | 0.6123439 | 0.934951451 |
| 0.719223151 | 0.506683087 | 0.6123772 | 0.934951451 |
| 1.23941371 | 0.506670962 | 0.612385708 | 0.934951451 |
| 3.234808039 | 0.50667026 | 0.612386201 | 0.934951451 |
| 0.126065427 | -0.506667875 | 0.612387875 | 0.934951451 |
| 1.591870947 | 0.506610459 | 0.612428169 | 0.934951451 |
| 0.253361488 | -0.506604537 | 0.612432324 | 0.934951451 |
| 0.47972167 | -0.506555939 | 0.61246643 | 0.934951451 |
| 0.212329949 | 0.50655393 | 0.612467841 | 0.934951451 |
| 1.149507243 | -0.506544608 | 0.612474383 | 0.934951451 |
| 1.538368382 | 0.506514006 | 0.61249586 | 0.934951451 |
| 3.239186814 | -0.50649881 | 0.612506525 | 0.934951451 |
| 0.646087705 | 0.50649471 | 0.612509402 | 0.934951451 |
| 2.083208024 | 0.506486597 | 0.612515096 | 0.934951451 |
| 0.538588452 | 0.506466429 | 0.612529251 | 0.934951451 |
| 3.231107849 | 0.506446503 | 0.612543236 | 0.934951451 |
| 0.638765499 | -0.506431582 | 0.612553708 | 0.934951451 |
| 0.150585541 | 0.506430598 | 0.612554399 | 0.934951451 |

| | | | |
|---|---|---|---|
| 0.730085205 | 0.506397489 | 0.612577637 | 0.934951822 |
| 0.288060318 | 0.506267507 | 0.61266887 | 0.934981029 |
| 0.321541874 | -0.506255007 | 0.612677644 | 0.934981029 |
| 1.08293764 | 0.506139152 | 0.612758967 | 0.934981029 |
| 1.535585912 | 0.506135195 | 0.612761745 | 0.934981029 |
| 0.530800545 | 0.506105238 | 0.612782774 | 0.934981029 |
| 2.659466341 | -0.506095311 | 0.612789742 | 0.934981029 |
| 1.142563947 | 0.506045726 | 0.61282455 | 0.934981029 |
| 0.387361895 | -0.506024664 | 0.612839335 | 0.934981029 |
| 0.505055835 | -0.505988141 | 0.612864975 | 0.934981029 |
| 1.580147092 | 0.505987406 | 0.612865491 | 0.934981029 |
| 0.314194592 | -0.50595286 | 0.612889743 | 0.934981029 |
| 1.558130803 | 0.505951053 | 0.612891011 | 0.934981029 |
| 0.672299167 | -0.505944339 | 0.612895725 | 0.934981029 |
| 2.665988682 | -0.505909855 | 0.612919933 | 0.934982878 |
| 0.131305771 | 0.505842798 | 0.612967011 | 0.935019612 |
| 1.526232279 | 0.505760931 | 0.613024489 | 0.935024899 |
| 1.207720483 | -0.505744593 | 0.613035959 | 0.935024899 |
| 2.113781886 | 0.505708894 | 0.613061024 | 0.935024899 |
| 0.261070652 | 0.505663613 | 0.613092817 | 0.935024899 |
| 0.354292185 | -0.505654562 | 0.613099171 | 0.935024899 |
| 0.323031693 | 0.50557288 | 0.613156524 | 0.935024899 |
| 0.177077089 | -0.505501663 | 0.61320653 | 0.935024899 |
| 0.862706784 | 0.505482088 | 0.613220276 | 0.935024899 |
| 0.412325911 | 0.505450346 | 0.613242566 | 0.935024899 |
| 0.370331051 | -0.505431888 | 0.613255526 | 0.935024899 |
| 2.083359261 | -0.505392916 | 0.613282894 | 0.935024899 |
| 0.228104613 | 0.505391482 | 0.613283901 | 0.935024899 |
| 0.233962507 | 0.505382666 | 0.613290091 | 0.935024899 |
| 0.930778996 | 0.505352453 | 0.613311308 | 0.935024899 |
| 0.22882619 | 0.505331103 | 0.613326301 | 0.935024899 |
| 2.646522405 | -0.505293059 | 0.613353017 | 0.935024899 |
| 1.53643445 | 0.505281077 | 0.613361432 | 0.935024899 |
| 0.833435907 | -0.505123491 | 0.613472103 | 0.935113216 |
| 2.603650082 | -0.505026307 | 0.613540359 | 0.935113216 |
| 0.172871668 | -0.505019538 | 0.613545113 | 0.935113216 |
| 0.558831282 | 0.50501504 | 0.613548272 | 0.935113216 |
| 0.444068254 | 0.505010387 | 0.61355154 | 0.935113216 |
| 0.738484692 | 0.505002097 | 0.613557363 | 0.935113216 |
| 0.174366696 | 0.504836948 | 0.613673363 | 0.935164317 |
| 1.058310053 | -0.50480467 | 0.613696036 | 0.935164317 |
| 0.600653973 | 0.504786602 | 0.613708727 | 0.935164317 |
| 0.120242412 | -0.504769406 | 0.613720806 | 0.935164317 |
| 1.577645922 | 0.504676079 | 0.613786365 | 0.935164317 |
| 3.232529908 | -0.504671882 | 0.613789313 | 0.935164317 |

| | | | |
|---|---|---|---|
| 0.29751673 | 0.504641777 | 0.613810462 | 0.935164317 |
| 2.118298108 | 0.504571447 | 0.613859868 | 0.935164317 |
| 2.118723242 | 0.504533496 | 0.61388653 | 0.935164317 |
| 3.231785676 | 0.504526114 | 0.613891716 | 0.935164317 |
| 3.237235979 | 0.504487545 | 0.613918813 | 0.935164317 |
| 3.235561542 | 0.504453882 | 0.613942462 | 0.935164317 |
| 0.17010181 | 0.504445749 | 0.613948176 | 0.935164317 |
| 1.630786069 | -0.504408946 | 0.613974033 | 0.935164317 |
| 0.304127007 | 0.504372035 | 0.613999966 | 0.935164317 |
| 1.076297105 | 0.504346253 | 0.61401808 | 0.935164317 |
| 2.709923387 | -0.504339079 | 0.61402312 | 0.935164317 |
| 1.123007463 | -0.504326221 | 0.614032154 | 0.935164317 |
| 0.366159763 | -0.504285707 | 0.61406062 | 0.935164317 |
| 0.17556455 | -0.504268509 | 0.614072704 | 0.935164317 |
| 0.223967065 | -0.504194408 | 0.614124769 | 0.935164317 |
| 0.383683536 | 0.504152053 | 0.614154531 | 0.935164317 |
| 1.647012943 | -0.504118693 | 0.614177972 | 0.935164317 |
| 0.996547115 | 0.50411461 | 0.61418084 | 0.935164317 |
| 1.15321171 | 0.504103009 | 0.614188992 | 0.935164317 |
| 0.391479371 | -0.50409047 | 0.614197804 | 0.935164317 |
| 3.233961937 | 0.503920154 | 0.614317487 | 0.935164317 |
| 0.224094026 | 0.50391844 | 0.614318692 | 0.935164317 |
| 0.449511919 | 0.503881318 | 0.614344779 | 0.935164317 |
| 1.168225313 | -0.503877786 | 0.614347262 | 0.935164317 |
| 1.186844582 | -0.503859161 | 0.61436035 | 0.935164317 |
| 2.049090037 | -0.503847347 | 0.614368653 | 0.935164317 |
| 0.334264659 | 0.503808405 | 0.614396021 | 0.935164317 |
| 0.400766046 | -0.5037806 | 0.614415562 | 0.935164317 |
| 0.454880288 | 0.503736128 | 0.614446817 | 0.935164317 |
| 0.557131166 | 0.503717019 | 0.614460247 | 0.935164317 |
| 1.131048935 | -0.50369469 | 0.614475941 | 0.935164317 |
| 2.086666739 | -0.503682369 | 0.6144846 | 0.935164317 |
| 0.204921978 | -0.50366088 | 0.614499703 | 0.935164317 |
| 3.238585034 | 0.503644918 | 0.614510922 | 0.935164317 |
| 2.033027101 | -0.503595078 | 0.614545952 | 0.935170096 |
| 0.178553428 | -0.503565277 | 0.614566898 | 0.935170096 |
| 0.222153004 | 0.503423073 | 0.614666853 | 0.935170096 |
| 0.574217173 | 0.503401992 | 0.614681672 | 0.935170096 |
| 0.304017378 | -0.503398461 | 0.614684154 | 0.935170096 |
| 0.304017378 | -0.503398461 | 0.614684154 | 0.935170096 |
| 0.303984668 | -0.503359789 | 0.614711337 | 0.935170096 |
| 1.172431864 | -0.503355084 | 0.614714645 | 0.935170096 |
| 1.27362851 | -0.503301364 | 0.614752408 | 0.935170096 |
| 0.097177236 | -0.503281966 | 0.614766044 | 0.935170096 |
| 0.416213306 | 0.50300986 | 0.61495734 | 0.935170096 |

| | | | |
|---|---|---|---|
| 1.208039227 | -0.502976779 | 0.614980598 | 0.935170096 |
| 2.067451972 | 0.502934269 | 0.615010487 | 0.935170096 |
| 0.446309257 | 0.502932763 | 0.615011545 | 0.935170096 |
| 2.708175518 | -0.502916015 | 0.615023321 | 0.935170096 |
| 0.668677818 | -0.502902084 | 0.615033116 | 0.935170096 |
| 2.732178298 | 0.502771285 | 0.615125084 | 0.935170096 |
| 3.234284589 | 0.502763187 | 0.615130778 | 0.935170096 |
| 1.213076507 | -0.502759823 | 0.615133144 | 0.935170096 |
| 1.10716225 | 0.50271971 | 0.61516135 | 0.935170096 |
| 3.234126678 | -0.502605928 | 0.615241361 | 0.935170096 |
| 0.463646543 | -0.502592821 | 0.615250578 | 0.935170096 |
| 0.198177835 | 0.502546253 | 0.615283325 | 0.935170096 |
| 1.035026997 | 0.502508483 | 0.615309887 | 0.935170096 |
| 0.176448636 | 0.502496284 | 0.615318466 | 0.935170096 |
| 2.641802761 | -0.502450823 | 0.615350436 | 0.935170096 |
| 2.021196453 | 0.502389294 | 0.615393708 | 0.935170096 |
| 0.617845481 | 0.502381316 | 0.61539932 | 0.935170096 |
| 0.499729331 | 0.502361731 | 0.615413093 | 0.935170096 |
| 1.253495005 | -0.502337691 | 0.615430001 | 0.935170096 |
| 0.627110478 | -0.502337047 | 0.615430454 | 0.935170096 |
| 0.250260092 | -0.502284972 | 0.615467078 | 0.935170096 |
| 3.237571858 | -0.502260767 | 0.615484103 | 0.935170096 |
| 0.406624243 | -0.502244173 | 0.615495774 | 0.935170096 |
| 0.071027707 | 0.502242609 | 0.615496874 | 0.935170096 |
| 1.196845055 | -0.502234401 | 0.615502647 | 0.935170096 |
| 1.009834877 | -0.502165975 | 0.615550775 | 0.935170096 |
| 1.009834877 | -0.502165975 | 0.615550775 | 0.935170096 |
| 1.009834877 | -0.502165975 | 0.615550775 | 0.935170096 |
| 1.009834877 | -0.502165975 | 0.615550775 | 0.935170096 |
| 0.26996241 | 0.502165706 | 0.615550964 | 0.935170096 |
| 0.371348054 | 0.502047867 | 0.61563385 | 0.935170096 |
| 2.144574467 | 0.502017424 | 0.615655265 | 0.935170096 |
| 0.609184044 | 0.501967741 | 0.615690213 | 0.935170096 |
| 0.176198739 | 0.501951729 | 0.615701476 | 0.935170096 |
| 0.472027278 | 0.501873574 | 0.615756455 | 0.935170096 |
| 1.173045564 | 0.501866235 | 0.615761618 | 0.935170096 |
| 0.233927007 | -0.501852521 | 0.615771265 | 0.935170096 |
| 0.985353195 | 0.501823498 | 0.615791682 | 0.935170096 |
| 1.143055603 | -0.501745182 | 0.615846778 | 0.935170096 |
| 0.552241881 | 0.501743574 | 0.615847909 | 0.935170096 |
| 2.719581338 | 0.501724179 | 0.615861554 | 0.935170096 |
| 0.1297957 | -0.501719631 | 0.615864754 | 0.935170096 |
| 3.230462477 | -0.501691787 | 0.615884343 | 0.935170096 |
| 1.023339934 | -0.501621573 | 0.615933741 | 0.935170096 |
| 0.650107874 | -0.501604456 | 0.615945784 | 0.935170096 |

| | | | |
|---|---|---|---|
| 1.192745461 | -0.501592025 | 0.61595453 | 0.935170096 |
| 1.192745461 | -0.501592025 | 0.61595453 | 0.935170096 |
| 1.192745461 | -0.501592025 | 0.61595453 | 0.935170096 |
| 1.585604916 | 0.501572949 | 0.615967952 | 0.935170096 |
| 0.70007699 | -0.501529182 | 0.615998746 | 0.935170096 |
| 0.636084935 | 0.50152599 | 0.616000991 | 0.935170096 |
| 0.730273729 | -0.501522836 | 0.616003211 | 0.935170096 |
| 0.113538952 | 0.501514751 | 0.616008899 | 0.935170096 |
| 0.18696611 | -0.501492909 | 0.616024267 | 0.935170096 |
| 0.18696611 | -0.501492909 | 0.616024267 | 0.935170096 |
| 1.612438173 | -0.501480813 | 0.616032778 | 0.935170096 |
| 0.519121922 | 0.501289399 | 0.616167465 | 0.935333012 |
| 3.231835745 | 0.501262907 | 0.616186107 | 0.935333012 |
| 0.547997767 | -0.501227806 | 0.616210807 | 0.935335585 |
| 0.151590231 | 0.501127517 | 0.616281382 | 0.935363017 |
| 1.180597364 | -0.501124708 | 0.616283359 | 0.935363017 |
| 0.293430722 | -0.501085063 | 0.616311258 | 0.935363017 |
| 0.349881646 | -0.501071361 | 0.616320902 | 0.935363017 |
| 1.247174894 | 0.501018521 | 0.616358088 | 0.935383603 |
| 1.162916891 | -0.500931772 | 0.616419141 | 0.935383603 |
| 2.125862244 | -0.500923884 | 0.616424693 | 0.935383603 |
| 0.211061063 | 0.500914086 | 0.616431589 | 0.935383603 |
| 0.452923616 | 0.500823582 | 0.616495288 | 0.935383603 |
| 0.055409454 | -0.500778442 | 0.616527059 | 0.935383603 |
| 0.198500168 | 0.500774691 | 0.616529699 | 0.935383603 |
| 0.743422819 | 0.50070699 | 0.616577352 | 0.935383603 |
| 0.237669267 | 0.500706487 | 0.616577706 | 0.935383603 |
| 1.67176778 | 0.500700417 | 0.616581979 | 0.935383603 |
| 0.088267966 | 0.500692526 | 0.616587533 | 0.935383603 |
| 0.131396003 | 0.500615703 | 0.616641609 | 0.935398976 |
| 0.236595193 | -0.50056023 | 0.616680657 | 0.935398976 |
| 0.150981056 | -0.500547175 | 0.616689847 | 0.935398976 |
| 0.600214548 | 0.500530907 | 0.616701299 | 0.935398976 |
| 3.231951595 | -0.500483113 | 0.616734944 | 0.935398976 |
| 1.544058531 | 0.500422436 | 0.616777659 | 0.935398976 |
| 0.196929022 | 0.500401254 | 0.616792571 | 0.935398976 |
| 0.125587593 | 0.50039724 | 0.616795396 | 0.935398976 |
| 0.099580202 | 0.500383987 | 0.616804726 | 0.935398976 |
| 0.829276615 | 0.50022544 | 0.616916347 | 0.935513119 |
| 0.100333978 | -0.500195393 | 0.616937502 | 0.935513119 |
| 0.566105149 | 0.500179034 | 0.61694902 | 0.935513119 |
| 2.649430009 | 0.500085775 | 0.617014682 | 0.935545545 |
| 1.187731349 | 0.5000833 | 0.617016425 | 0.935545545 |
| 3.231125005 | 0.500041611 | 0.617045778 | 0.935555163 |
| 1.205046738 | -0.499991537 | 0.617081036 | 0.935573732 |

| | | | |
|---|---|---|---|
| 0.105215596 | 0.499868115 | 0.617167945 | 0.935624242 |
| 1.18114432 | -0.499857687 | 0.617175288 | 0.935624242 |
| 0.691522125 | 0.499846185 | 0.617183387 | 0.935624242 |
| 1.569198109 | -0.49980738 | 0.617210713 | 0.935630781 |
| 1.062137888 | -0.499709939 | 0.617279333 | 0.935671782 |
| 0.327991553 | -0.499692935 | 0.617291308 | 0.935671782 |
| 3.229457031 | 0.499596171 | 0.617359455 | 0.935671782 |
| 0.525897467 | 0.499560798 | 0.617384367 | 0.935671782 |
| 0.327247413 | -0.499557982 | 0.617386351 | 0.935671782 |
| 0.278048976 | 0.499504985 | 0.617423676 | 0.935671782 |
| 0.384984223 | -0.499477556 | 0.617442994 | 0.935671782 |
| 2.036624239 | 0.499469269 | 0.617448831 | 0.935671782 |
| 0.09036255 | -0.499455942 | 0.617458217 | 0.935671782 |
| 0.31905273 | -0.499442205 | 0.617467893 | 0.935671782 |
| 2.060507378 | 0.499334465 | 0.617543779 | 0.935727709 |
| 2.619810467 | 0.499302991 | 0.617565949 | 0.935727709 |
| 0.226774336 | 0.499245194 | 0.61760666 | 0.935727709 |
| 1.565713479 | 0.499240811 | 0.617609747 | 0.935727709 |
| 1.100777265 | -0.499199546 | 0.617638814 | 0.935727709 |
| 0.216276395 | 0.499193764 | 0.617642888 | 0.935727709 |
| 0.43024628 | -0.499104472 | 0.617705787 | 0.935773669 |
| 0.620304022 | -0.499085352 | 0.617719256 | 0.935773669 |
| 0.270821804 | -0.499038772 | 0.61775207 | 0.935777489 |
| 3.229891255 | -0.49895804 | 0.617808944 | 0.935777489 |
| 0.233668956 | 0.498955147 | 0.617810982 | 0.935777489 |
| 0.205737173 | -0.498944196 | 0.617818698 | 0.935777489 |
| 2.078771635 | 0.498895176 | 0.617853233 | 0.935777489 |
| 0.114187762 | -0.498879868 | 0.617864017 | 0.935777489 |
| 0.293123983 | -0.498853083 | 0.617882888 | 0.935777489 |
| 0.339346121 | 0.498783045 | 0.617932233 | 0.935817363 |
| 0.594891476 | -0.49866247 | 0.618017188 | 0.93591116 |
| 0.588930195 | 0.498616648 | 0.618049474 | 0.935925194 |
| 0.647924356 | 0.498567443 | 0.618084146 | 0.935926492 |
| 1.676738015 | -0.498536217 | 0.618106149 | 0.935926492 |
| 0.159054467 | 0.498502264 | 0.618130074 | 0.935926492 |
| 0.138075912 | 0.498454251 | 0.618163907 | 0.935926492 |
| 2.100239049 | -0.498452091 | 0.618165429 | 0.935926492 |
| 2.632662926 | -0.49830302 | 0.61827048 | 0.935936963 |
| 0.087501013 | -0.498279584 | 0.618286995 | 0.935936963 |
| 0.276248184 | -0.498275757 | 0.618289693 | 0.935936963 |
| 0.4538136 | -0.49826069 | 0.618300311 | 0.935936963 |
| 0.193738337 | 0.498253763 | 0.618305193 | 0.935936963 |
| 0.247738925 | -0.498245217 | 0.618311215 | 0.935936963 |
| 0.438224839 | -0.49821362 | 0.618333484 | 0.935936963 |
| 0.652768371 | -0.498145727 | 0.618381332 | 0.935974544 |

| | | | |
|---|---|---|---|
| 0.549025372 | -0.498030239 | 0.618462729 | 0.935985727 |
| 1.630384488 | 0.498016381 | 0.618472496 | 0.935985727 |
| 0.172181457 | 0.498008825 | 0.618477822 | 0.935985727 |
| 2.617375019 | -0.497923743 | 0.618537791 | 0.935985727 |
| 1.273104154 | -0.497918344 | 0.618541597 | 0.935985727 |
| 1.165160763 | 0.497913124 | 0.618545277 | 0.935985727 |
| 3.232597061 | 0.497906611 | 0.618549867 | 0.935985727 |
| 0.249574444 | 0.497839983 | 0.618596832 | 0.936010929 |
| 0.400864962 | 0.497817664 | 0.618612565 | 0.936010929 |
| 0.252110226 | 0.497770978 | 0.618645474 | 0.936012375 |
| 0.289328498 | 0.49775099 | 0.618659564 | 0.936012375 |
| 0.080091376 | 0.497671219 | 0.618715797 | 0.936038016 |
| 2.125143321 | -0.497622381 | 0.618750226 | 0.936038016 |
| 1.221233545 | -0.497607194 | 0.618760932 | 0.936038016 |
| 0.526027437 | 0.497559026 | 0.618794889 | 0.936038016 |
| 0.959206024 | 0.497515763 | 0.61882539 | 0.936038016 |
| 0.113994606 | 0.497467726 | 0.618859257 | 0.936038016 |
| 0.660591232 | 0.497414647 | 0.618896679 | 0.936038016 |
| 3.23472655 | -0.497393856 | 0.618911338 | 0.936038016 |
| 0.191274644 | -0.497386767 | 0.618916336 | 0.936038016 |
| 0.222830467 | 0.497374319 | 0.618925112 | 0.936038016 |
| 0.604017054 | 0.497367732 | 0.618929756 | 0.936038016 |
| 0.172448644 | -0.497317903 | 0.618964889 | 0.936056331 |
| 0.42741685 | 0.49710498 | 0.619115023 | 0.936248554 |
| 0.381755545 | 0.496964985 | 0.619213744 | 0.936363015 |
| 1.003133462 | 0.49688434 | 0.619270615 | 0.936370725 |
| 0.322831421 | -0.496859023 | 0.61928847 | 0.936370725 |
| 0.419011295 | 0.49683127 | 0.619308042 | 0.936370725 |
| 0.096141518 | 0.496801314 | 0.619329168 | 0.936370725 |
| 0.195402553 | 0.496794472 | 0.619333994 | 0.936370725 |
| 0.182608378 | 0.496717006 | 0.619388628 | 0.936418505 |
| 2.64389458 | 0.496602757 | 0.619469209 | 0.936473611 |
| 0.218752452 | -0.496597791 | 0.619472711 | 0.936473611 |
| 0.155377997 | -0.496567357 | 0.619494177 | 0.936473611 |
| 0.633460993 | -0.496528839 | 0.619521346 | 0.936479863 |
| 1.060549896 | -0.496495072 | 0.619545164 | 0.936481049 |
| 0.109205476 | -0.496368636 | 0.619634349 | 0.936506812 |
| 0.087966721 | 0.496354101 | 0.619644603 | 0.936506812 |
| 2.124938392 | 0.496351783 | 0.619646238 | 0.936506812 |
| 0.383131671 | -0.496313851 | 0.619672995 | 0.936506812 |
| 2.054808808 | -0.496307641 | 0.619677376 | 0.936506812 |
| 1.164212666 | -0.496252058 | 0.619716586 | 0.936531258 |
| 0.790382731 | -0.496200648 | 0.619752854 | 0.936551255 |
| 0.218306612 | 0.496152275 | 0.61978698 | 0.936568015 |
| 0.716987859 | 0.49605026 | 0.619858952 | 0.936626145 |

| | | | |
| --- | --- | --- | --- |
| 0.635828772 | -0.496032444 | 0.619871521 | 0.936626145 |
| 0.958999688 | 0.495961097 | 0.619921859 | 0.936660511 |
| 0.450203276 | -0.49588812 | 0.619973348 | 0.936660511 |
| 0.165750534 | 0.495871497 | 0.619985077 | 0.936660511 |
| 1.138895793 | -0.4958696 | 0.619986415 | 0.936660511 |
| 1.15365964 | -0.495770501 | 0.62005634 | 0.93671077 |
| 2.657034275 | 0.495714514 | 0.620095846 | 0.93671077 |
| 0.252573929 | -0.495702422 | 0.620104378 | 0.93671077 |
| 0.285332817 | 0.495652468 | 0.620139628 | 0.93671077 |
| 2.674750586 | -0.495537067 | 0.620221064 | 0.93671077 |
| 0.32062226 | -0.495515371 | 0.620236375 | 0.93671077 |
| 0.293523142 | 0.495496815 | 0.62024947 | 0.93671077 |
| 0.285895066 | 0.495493735 | 0.620251643 | 0.93671077 |
| 0.226907144 | -0.495476834 | 0.62026357 | 0.93671077 |
| 1.686706716 | -0.495466442 | 0.620270904 | 0.93671077 |
| 2.082668707 | -0.495463319 | 0.620273109 | 0.93671077 |
| 0.134553797 | -0.495372735 | 0.620337037 | 0.936772517 |
| 0.127480751 | 0.495328881 | 0.620367987 | 0.936776747 |
| 0.78946477 | -0.495303474 | 0.620385919 | 0.936776747 |
| 0.248238751 | -0.495269602 | 0.620409826 | 0.936778055 |
| 0.170464326 | 0.495222956 | 0.620442748 | 0.936792976 |
| 0.200953408 | -0.495123199 | 0.620513159 | 0.936824746 |
| 3.233790212 | 0.495093835 | 0.620533886 | 0.936824746 |
| 0.679146229 | -0.495069567 | 0.620551015 | 0.936824746 |
| 0.296856597 | 0.495048182 | 0.62056611 | 0.936824746 |
| 0.12482336 | 0.495029924 | 0.620578998 | 0.936824746 |
| 0.753368542 | -0.494952645 | 0.620633548 | 0.936865963 |
| 0.67879568 | 0.494925958 | 0.620652386 | 0.936865963 |
| 0.58771129 | 0.494809877 | 0.620734331 | 0.936930529 |
| 2.66674734 | 0.494800079 | 0.620741248 | 0.936930529 |
| 0.489484985 | -0.49476283 | 0.620767545 | 0.936935438 |
| 1.615811008 | 0.494717466 | 0.620799571 | 0.936948994 |
| 1.012618978 | -0.494628113 | 0.620862654 | 0.93700942 |
| 1.111004489 | -0.494476651 | 0.620969592 | 0.937136026 |
| 0.103077019 | 0.494354171 | 0.621056074 | 0.937184969 |
| 0.267115951 | -0.494348063 | 0.621060387 | 0.937184969 |
| 1.70700334 | 0.494307285 | 0.621089181 | 0.937184969 |
| 1.085345151 | -0.494241787 | 0.621135431 | 0.937184969 |
| 2.686087004 | -0.494206675 | 0.621160226 | 0.937184969 |
| 1.0818347 | 0.494206047 | 0.62116067 | 0.937184969 |
| 0.245586806 | -0.494202215 | 0.621163376 | 0.937184969 |
| 0.117020298 | 0.494161678 | 0.621192001 | 0.93719338 |
| 0.403573631 | 0.494055051 | 0.621267301 | 0.937272205 |
| 2.70668789 | 0.493918342 | 0.621363851 | 0.937370782 |
| 0.321009112 | -0.493897242 | 0.621378753 | 0.937370782 |

| | | | |
|---|---|---|---|
| 3.239493553 | 0.493798569 | 0.621448444 | 0.937422198 |
| 0.736217789 | -0.493783696 | 0.621458949 | 0.937422198 |
| 3.231913707 | 0.493750989 | 0.62148205 | 0.937422266 |
| 0.216027355 | 0.493690679 | 0.621524649 | 0.937451742 |
| 2.604436924 | 0.493616025 | 0.621577381 | 0.9374965 |
| 0.46560548 | -0.493477983 | 0.621674893 | 0.937576041 |
| 2.076629223 | 0.493476079 | 0.621676238 | 0.937576041 |
| 2.039493688 | -0.493371404 | 0.621750184 | 0.937638464 |
| 0.559372026 | -0.493265245 | 0.621825182 | 0.937638464 |
| 0.559372026 | -0.493265245 | 0.621825182 | 0.937638464 |
| 0.565097217 | 0.493265154 | 0.621825247 | 0.937638464 |
| 0.78548558 | 0.493225373 | 0.621853351 | 0.937638464 |
| 0.93913294 | 0.493221627 | 0.621855998 | 0.937638464 |
| 0.282370583 | 0.493112971 | 0.621932766 | 0.93771944 |
| 0.197486505 | -0.493025618 | 0.621994486 | 0.937777722 |
| 0.392983491 | 0.492986274 | 0.622022286 | 0.93778486 |
| 2.642433576 | 0.492929148 | 0.622062651 | 0.937810941 |
| 1.045031406 | 0.492879826 | 0.622097503 | 0.937817003 |
| 0.332945721 | 0.49277698 | 0.622170178 | 0.937817003 |
| 1.599740677 | -0.492748728 | 0.622190143 | 0.937817003 |
| 0.252660571 | -0.492718496 | 0.622211507 | 0.937817003 |
| 1.604210637 | 0.492688416 | 0.622232764 | 0.937817003 |
| 2.704675418 | -0.49268758 | 0.622233355 | 0.937817003 |
| 3.228593403 | 0.492660153 | 0.622252737 | 0.937817003 |
| 2.582306155 | 0.492634738 | 0.622270698 | 0.937817003 |
| 1.239350668 | 0.49262969 | 0.622274266 | 0.937817003 |
| 3.230486995 | -0.492538118 | 0.622338982 | 0.937879771 |
| 0.32844794 | -0.492475731 | 0.622383074 | 0.937911454 |
| 1.077860259 | -0.492317 | 0.622495264 | 0.937974511 |
| 0.433743159 | -0.492287429 | 0.622516166 | 0.937974511 |
| 0.301198391 | -0.492201018 | 0.622577245 | 0.937974511 |
| 0.156856558 | 0.492173598 | 0.622596627 | 0.937974511 |
| 0.426269951 | 0.492162595 | 0.622604405 | 0.937974511 |
| 0.709832039 | 0.492162037 | 0.622604799 | 0.937974511 |
| 0.118849458 | 0.492131901 | 0.622626102 | 0.937974511 |
| 1.656763969 | 0.492080319 | 0.622662565 | 0.937974511 |
| 0.155748058 | -0.492047703 | 0.622685621 | 0.937974511 |
| 1.606967615 | -0.492029118 | 0.622698759 | 0.937974511 |
| 0.27431666 | 0.492014444 | 0.622709133 | 0.937974511 |
| 0.306226045 | 0.492004536 | 0.622716137 | 0.937974511 |
| 1.689055042 | 0.491963136 | 0.622745404 | 0.937974511 |
| 0.121525111 | 0.491912848 | 0.622780955 | 0.937974511 |
| 2.029204445 | -0.49190116 | 0.622789218 | 0.937974511 |
| 3.23261808 | 0.491894346 | 0.622794036 | 0.937974511 |
| 0.688628851 | 0.49182424 | 0.622843599 | 0.938005974 |

| | | | |
|---|---|---|---|
| 0.759544498 | 0.491761074 | 0.622888257 | 0.938005974 |
| 2.051167185 | -0.491745382 | 0.622899352 | 0.938005974 |
| 2.038141557 | 0.491691148 | 0.622937697 | 0.938005974 |
| 0.159995866 | -0.491678389 | 0.622946718 | 0.938005974 |
| 0.462859341 | -0.491637064 | 0.622975937 | 0.938005974 |
| 0.452230913 | 0.491603586 | 0.622999608 | 0.938005974 |
| 0.097782963 | 0.491595042 | 0.623005649 | 0.938005974 |
| 1.244966894 | -0.491571122 | 0.623022562 | 0.938005974 |
| 0.416764768 | 0.491481334 | 0.623086051 | 0.938066824 |
| 0.759088066 | -0.491426632 | 0.623124732 | 0.938090323 |
| 0.223044849 | -0.491364344 | 0.623168778 | 0.938121897 |
| 0.582237256 | 0.491309661 | 0.623207448 | 0.938145374 |
| 0.496231525 | -0.491199288 | 0.623285502 | 0.938228136 |
| 0.442873156 | -0.491101028 | 0.623354994 | 0.938298003 |
| 0.128066131 | 0.491014368 | 0.623416285 | 0.938353044 |
| 0.313986123 | -0.490952095 | 0.62346033 | 0.938353044 |
| 2.623653462 | 0.490937901 | 0.623470369 | 0.938353044 |
| 0.712138891 | 0.490918804 | 0.623483877 | 0.938353044 |
| 1.119771136 | -0.490863026 | 0.62352333 | 0.938377685 |
| 1.143962387 | 0.490801955 | 0.623566527 | 0.9383786 |
| 1.178246499 | -0.490765526 | 0.623592295 | 0.9383786 |
| 0.429871654 | -0.490744806 | 0.623606952 | 0.9383786 |
| 0.668366746 | -0.490728796 | 0.623618277 | 0.9383786 |
| 0.733468601 | -0.490699025 | 0.623639336 | 0.9383786 |
| 0.139937686 | 0.490567085 | 0.623732672 | 0.938414131 |
| 0.2837015 | -0.490520752 | 0.623765449 | 0.938414131 |
| 1.998851357 | 0.490508564 | 0.623774071 | 0.938414131 |
| 0.117189267 | 0.490496626 | 0.623782517 | 0.938414131 |
| 0.515657159 | 0.490352617 | 0.6238844 | 0.938414131 |
| 0.28203238 | -0.490295883 | 0.62392454 | 0.938414131 |
| 2.091381734 | 0.490287908 | 0.623930182 | 0.938414131 |
| 2.109268659 | -0.490246592 | 0.623959415 | 0.938414131 |
| 1.106399248 | 0.490202786 | 0.62399041 | 0.938414131 |
| 0.471046671 | -0.490186522 | 0.624001918 | 0.938414131 |
| 0.278694357 | -0.490138729 | 0.624035734 | 0.938414131 |
| 2.111225092 | -0.49012506 | 0.624045406 | 0.938414131 |
| 0.567309588 | -0.490120133 | 0.624048892 | 0.938414131 |
| 0.29681037 | -0.490080445 | 0.624076975 | 0.938414131 |
| 2.096395982 | -0.490050382 | 0.624098248 | 0.938414131 |
| 0.170843646 | -0.490046834 | 0.624100758 | 0.938414131 |
| 1.622062859 | -0.490043308 | 0.624103253 | 0.938414131 |
| 0.707550989 | -0.490003988 | 0.624131077 | 0.938414131 |
| 0.307708728 | -0.489979473 | 0.624148425 | 0.938414131 |
| 0.311128757 | -0.489958636 | 0.624163169 | 0.938414131 |
| 0.406427109 | 0.489952346 | 0.624167621 | 0.938414131 |

| | | | |
|---|---|---|---|
| 0.519588444 | -0.489912089 | 0.624196108 | 0.938414131 |
| 1.690988137 | -0.489901638 | 0.624203504 | 0.938414131 |
| 0.251835666 | -0.489882727 | 0.624216887 | 0.938414131 |
| 0.210193184 | -0.48978919 | 0.624283081 | 0.938453183 |
| 0.215821627 | -0.489780788 | 0.624289027 | 0.938453183 |
| 2.677890267 | -0.4897379 | 0.624319379 | 0.938464112 |
| 1.051914084 | 0.489655128 | 0.62437796 | 0.938488942 |
| 0.595815362 | -0.489601804 | 0.6244157 | 0.938488942 |
| 2.070960245 | -0.489573663 | 0.624435617 | 0.938488942 |
| 2.032664017 | -0.489548132 | 0.624453687 | 0.938488942 |
| 0.154892377 | -0.489540789 | 0.624458885 | 0.938488942 |
| 0.161212435 | 0.489514861 | 0.624477236 | 0.938488942 |
| 0.514776874 | -0.489484821 | 0.624498499 | 0.938488942 |
| 0.335604527 | -0.489453656 | 0.624520557 | 0.938488942 |
| 0.317243552 | 0.489301488 | 0.624628268 | 0.938616111 |
| 0.142833161 | 0.489246488 | 0.624667201 | 0.938637969 |
| 0.41999507 | -0.489205353 | 0.62469632 | 0.938637969 |
| 0.474354011 | 0.489176422 | 0.624716801 | 0.938637969 |
| 0.117909537 | -0.489150489 | 0.624735159 | 0.938637969 |
| 0.486415964 | 0.489048814 | 0.624807138 | 0.938675823 |
| 1.183097509 | 0.489035084 | 0.624816859 | 0.938675823 |
| 0.68920422 | 0.488987039 | 0.624850873 | 0.938675823 |
| 0.477220244 | 0.488984455 | 0.624852702 | 0.938675823 |
| 0.511482791 | -0.488732489 | 0.625031099 | 0.93886793 |
| 0.352134888 | 0.488719268 | 0.625040461 | 0.93886793 |
| 0.80938981 | -0.488705996 | 0.625049858 | 0.93886793 |
| 2.090533719 | -0.488569007 | 0.62514686 | 0.938978944 |
| 2.101610847 | 0.488516597 | 0.625183973 | 0.938999998 |
| 0.148315871 | 0.488465493 | 0.625220162 | 0.939011465 |
| 1.60728665 | -0.488440589 | 0.625237798 | 0.939011465 |
| 0.154468808 | -0.488358743 | 0.62529576 | 0.939049557 |
| 2.101734999 | -0.48827053 | 0.625358233 | 0.939049557 |
| 0.363660981 | -0.488263026 | 0.625363548 | 0.939049557 |
| 1.186066764 | -0.488242918 | 0.625377788 | 0.939049557 |
| 0.567107408 | -0.488241712 | 0.625378643 | 0.939049557 |
| 0.380883509 | -0.488141649 | 0.625449512 | 0.939051061 |
| 1.515048322 | 0.488141311 | 0.625449752 | 0.939051061 |
| 1.699562781 | 0.488109339 | 0.625472397 | 0.939051061 |
| 2.083875822 | 0.488074029 | 0.625497406 | 0.939051061 |
| 2.6316728 | 0.488038062 | 0.625522881 | 0.939051061 |
| 2.626832378 | 0.488035174 | 0.625524927 | 0.939051061 |
| 0.961124 | -0.487945548 | 0.625588411 | 0.939051061 |
| 0.265476734 | 0.487929796 | 0.625599568 | 0.939051061 |
| 0.326903364 | 0.487884531 | 0.625631632 | 0.939051061 |
| 0.775682991 | -0.487873766 | 0.625639257 | 0.939051061 |

| | | | |
|---|---|---|---|
| 1.181857798 | -0.487836254 | 0.62566583 | 0.939051061 |
| 0.358587355 | -0.487808455 | 0.625685522 | 0.939051061 |
| 0.493939261 | 0.487791883 | 0.625697261 | 0.939051061 |
| 3.236588746 | -0.487761109 | 0.625719062 | 0.939051061 |
| 0.429970829 | 0.487747137 | 0.62572896 | 0.939051061 |
| 2.647196966 | -0.487684195 | 0.625773549 | 0.939051061 |
| 0.1931655 | -0.487681467 | 0.625775481 | 0.939051061 |
| 0.31073687 | -0.48765338 | 0.625795378 | 0.939051061 |
| 1.609768139 | -0.487548182 | 0.625869907 | 0.939059735 |
| 0.956711064 | 0.48751132 | 0.625896023 | 0.939059735 |
| 0.775465504 | 0.48750866 | 0.625897908 | 0.939059735 |
| 0.188865049 | -0.487476208 | 0.625920899 | 0.939059735 |
| 0.152024581 | 0.487455444 | 0.62593561 | 0.939059735 |
| 2.641307256 | 0.487435029 | 0.625950075 | 0.939059735 |
| 2.043392636 | -0.487379402 | 0.625989488 | 0.939059735 |
| 0.680620571 | 0.487367853 | 0.625997671 | 0.939059735 |
| 0.24300179 | -0.487277497 | 0.626061693 | 0.939059735 |
| 3.242900614 | -0.487204955 | 0.626113094 | 0.939059735 |
| 0.539445127 | -0.487188263 | 0.626124922 | 0.939059735 |
| 2.642111142 | -0.487184987 | 0.626127243 | 0.939059735 |
| 3.237202329 | 0.487179046 | 0.626131453 | 0.939059735 |
| 1.146777528 | 0.487171484 | 0.626136812 | 0.939059735 |
| 2.761113158 | -0.487156249 | 0.626147607 | 0.939059735 |
| 1.51356993 | -0.487035931 | 0.626232868 | 0.939112953 |
| 0.699746572 | 0.48700649 | 0.626253732 | 0.939112953 |
| 1.186365781 | -0.486967014 | 0.626281707 | 0.939112953 |
| 0.470825143 | -0.486897177 | 0.6263312 | 0.939112953 |
| 2.602944343 | 0.486888301 | 0.62633749 | 0.939112953 |
| 0.283363608 | 0.486843098 | 0.626369526 | 0.939112953 |
| 0.580044809 | -0.486803896 | 0.626397309 | 0.939112953 |
| 1.18830643 | -0.486796667 | 0.626402432 | 0.939112953 |
| 0.167795149 | -0.48676553 | 0.626424501 | 0.939112953 |
| 0.248880769 | -0.486733264 | 0.626447369 | 0.939112953 |
| 2.100492036 | 0.486725636 | 0.626452775 | 0.939112953 |
| 1.598793659 | -0.486715067 | 0.626460266 | 0.939112953 |
| 0.642204856 | -0.486622063 | 0.626526185 | 0.939142541 |
| 0.256714801 | -0.486610522 | 0.626534366 | 0.939142541 |
| 0.146948564 | 0.486589452 | 0.6265493 | 0.939142541 |
| 0.684017681 | -0.48638218 | 0.626696223 | 0.939276397 |
| 0.495428842 | -0.48636846 | 0.626705949 | 0.939276397 |
| 3.23446174 | 0.486365696 | 0.626707908 | 0.939276397 |
| 0.086238785 | 0.48612645 | 0.626877515 | 0.939495964 |
| 2.665780061 | 0.486030524 | 0.626945525 | 0.939563256 |
| 0.680678991 | 0.485996541 | 0.626969619 | 0.939564733 |
| 2.027104074 | -0.485935466 | 0.627012922 | 0.93958441 |

| | | | |
|---|---|---|---|
| 0.15115661 | -0.485905211 | 0.627034373 | 0.93958441 |
| 0.282343742 | -0.485880242 | 0.627052078 | 0.93958441 |
| 1.592265654 | -0.485790137 | 0.627115968 | 0.93963367 |
| 3.239551585 | 0.48569976 | 0.627180054 | 0.93963367 |
| 0.449357602 | 0.485639223 | 0.627222982 | 0.93963367 |
| 0.549337265 | 0.48561762 | 0.627238301 | 0.93963367 |
| 0.708138244 | 0.485582336 | 0.627263323 | 0.93963367 |
| 0.236969837 | -0.485568387 | 0.627273215 | 0.93963367 |
| 1.134648789 | -0.485564778 | 0.627275774 | 0.93963367 |
| 3.236933788 | 0.485490906 | 0.627328162 | 0.93963367 |
| 3.234871293 | -0.485454024 | 0.627354318 | 0.93963367 |
| 3.234871293 | -0.485454024 | 0.627354318 | 0.93963367 |
| 1.6609421 | 0.485423959 | 0.627375641 | 0.93963367 |
| 3.238000914 | 0.48532362 | 0.627446803 | 0.93963367 |
| 3.236884816 | -0.485302125 | 0.627462049 | 0.93963367 |
| 3.23038223 | 0.485234261 | 0.627510182 | 0.93963367 |
| 3.23038223 | 0.485234261 | 0.627510182 | 0.93963367 |
| 2.112720872 | -0.485233216 | 0.627510922 | 0.93963367 |
| 2.103619935 | -0.485203314 | 0.627532132 | 0.93963367 |
| 0.516614645 | 0.485199148 | 0.627535086 | 0.93963367 |
| 1.619579882 | -0.485163992 | 0.627560022 | 0.93963367 |
| 2.642759998 | -0.485153363 | 0.627567561 | 0.93963367 |
| 0.460242716 | -0.485149535 | 0.627570276 | 0.93963367 |
| 0.608031579 | -0.485005922 | 0.627672145 | 0.939751586 |
| 2.076998176 | 0.484894663 | 0.627751068 | 0.939807842 |
| 2.667823841 | -0.484887783 | 0.627755949 | 0.939807842 |
| 0.504771923 | 0.484851 | 0.627782043 | 0.939812301 |
| 0.291240205 | -0.484777766 | 0.627833996 | 0.939855472 |
| 3.241773039 | 0.484536763 | 0.62800498 | 0.939940221 |
| 1.623405918 | -0.484511349 | 0.628023012 | 0.939940221 |
| 0.204330803 | 0.484468837 | 0.628053175 | 0.939940221 |
| 1.183121649 | -0.48445867 | 0.628060389 | 0.939940221 |
| 0.301406157 | 0.484440759 | 0.628073098 | 0.939940221 |
| 2.092805317 | 0.484427193 | 0.628082724 | 0.939940221 |
| 2.64874674 | 0.484400755 | 0.628101483 | 0.939940221 |
| 1.556356492 | -0.484390787 | 0.628108556 | 0.939940221 |
| 0.116555661 | -0.484379078 | 0.628116864 | 0.939940221 |
| 1.653970474 | -0.484372133 | 0.628121792 | 0.939940221 |
| 0.353804284 | -0.484273343 | 0.628191892 | 0.939976977 |
| 0.561078886 | 0.484272355 | 0.628192593 | 0.939976977 |
| 0.656325826 | -0.484153342 | 0.628277047 | 0.940068752 |
| 1.573249182 | 0.484085593 | 0.628325125 | 0.940106092 |
| 0.272920535 | -0.483985957 | 0.628395835 | 0.940165694 |
| 0.255819334 | 0.483964297 | 0.628411208 | 0.940165694 |
| 0.777919343 | -0.483877439 | 0.628472853 | 0.940188824 |

| | | | |
|---|---|---|---|
| 0.264530195 | 0.483867048 | 0.628480228 | 0.940188824 |
| 1.032684284 | -0.483844767 | 0.628496041 | 0.940188824 |
| 0.246291402 | 0.483751527 | 0.62856222 | 0.940201047 |
| 1.184461477 | -0.4837443 | 0.628567349 | 0.940201047 |
| 3.235116919 | 0.483735252 | 0.628573771 | 0.940201047 |
| 0.194159339 | -0.483627258 | 0.628650426 | 0.940201047 |
| 0.553292206 | -0.483616781 | 0.628657863 | 0.940201047 |
| 0.793104523 | -0.483457035 | 0.62877126 | 0.940201047 |
| 0.145317783 | 0.483434271 | 0.628787419 | 0.940201047 |
| 2.19253448 | 0.483414606 | 0.628801379 | 0.940201047 |
| 2.19253448 | 0.483414606 | 0.628801379 | 0.940201047 |
| 2.19253448 | 0.483414606 | 0.628801379 | 0.940201047 |
| 0.201005739 | -0.483350854 | 0.628846637 | 0.940201047 |
| 2.635553185 | 0.483278053 | 0.628898321 | 0.940201047 |
| 0.218909613 | 0.483261856 | 0.62890982 | 0.940201047 |
| 0.19352636 | -0.483248354 | 0.628919406 | 0.940201047 |
| 0.514376019 | -0.483237468 | 0.628927134 | 0.940201047 |
| 0.176691146 | -0.483212632 | 0.628944767 | 0.940201047 |
| 1.230924412 | -0.48318827 | 0.628962063 | 0.940201047 |
| 3.238369684 | 0.483120649 | 0.629010073 | 0.940201047 |
| 0.664375921 | 0.483113956 | 0.629014826 | 0.940201047 |
| 0.380476203 | 0.483112512 | 0.629015851 | 0.940201047 |
| 0.260458484 | -0.483097181 | 0.629026735 | 0.940201047 |
| 0.31806497 | -0.483087735 | 0.629033442 | 0.940201047 |
| 0.113095128 | 0.483057215 | 0.629055112 | 0.940201047 |
| 0.211851626 | 0.483047805 | 0.629061793 | 0.940201047 |
| 3.235296931 | 0.482974654 | 0.629113733 | 0.940201047 |
| 0.62398524 | 0.482956748 | 0.629126447 | 0.940201047 |
| 1.652944523 | 0.482916438 | 0.629155069 | 0.940201047 |
| 0.813498951 | 0.482897469 | 0.629168539 | 0.940201047 |
| 2.070080222 | -0.482888615 | 0.629174826 | 0.940201047 |
| 0.349276922 | 0.482774421 | 0.629255915 | 0.940225065 |
| 0.247969225 | 0.482768415 | 0.62926018 | 0.940225065 |
| 2.127130346 | -0.482741782 | 0.629279092 | 0.940225065 |
| 0.556842096 | -0.482735418 | 0.629283612 | 0.940225065 |
| 1.107312186 | 0.482703152 | 0.629306525 | 0.940225065 |
| 0.648603639 | 0.48259459 | 0.629383621 | 0.940305698 |
| 0.181787893 | -0.482446964 | 0.629488465 | 0.940404031 |
| 0.926630257 | -0.482417565 | 0.629509346 | 0.940404031 |
| 3.237523087 | 0.482404214 | 0.629518828 | 0.940404031 |
| 2.069193261 | 0.482365093 | 0.629546614 | 0.940410986 |
| 2.105834464 | -0.482295788 | 0.629595839 | 0.940423499 |
| 0.140724052 | 0.482272575 | 0.629612327 | 0.940423499 |
| 0.115238712 | -0.482255605 | 0.629624381 | 0.940423499 |
| 2.67057678 | 0.482221179 | 0.629648834 | 0.940425475 |

| | | | |
|---|---|---|---|
| 0.358390219 | 0.482121105 | 0.629719918 | 0.940492355 |
| 0.170279186 | -0.482093009 | 0.629739876 | 0.940492355 |
| 0.27693573 | 0.482008298 | 0.629800052 | 0.940547677 |
| 0.800512852 | 0.48196237 | 0.629832678 | 0.940561853 |
| 0.136475811 | 0.481924578 | 0.629859526 | 0.9405674 |
| 0.683736911 | 0.481788763 | 0.629956013 | 0.940646526 |
| 0.269406067 | -0.481784862 | 0.629958784 | 0.940646526 |
| 0.728982502 | -0.481722017 | 0.630003433 | 0.940670469 |
| 0.365311383 | 0.481695136 | 0.630022532 | 0.940670469 |
| 0.10260034 | 0.481657509 | 0.630049266 | 0.940670469 |
| 0.243057929 | -0.481597647 | 0.630091798 | 0.940670469 |
| 3.239156092 | 0.481571069 | 0.630110682 | 0.940670469 |
| 0.134029083 | 0.481524278 | 0.630143929 | 0.940670469 |
| 0.364368055 | -0.481519977 | 0.630146985 | 0.940670469 |
| 0.420785649 | 0.481501789 | 0.630159908 | 0.940670469 |
| 1.548022933 | 0.481467689 | 0.630184138 | 0.940672101 |
| 2.110724927 | -0.481418433 | 0.630219138 | 0.94068981 |
| 0.140490355 | -0.481337136 | 0.630276908 | 0.940721593 |
| 1.177347664 | -0.481306492 | 0.630298684 | 0.940721593 |
| 0.146748239 | 0.481290787 | 0.630309844 | 0.940721593 |
| 0.106491969 | -0.481229357 | 0.630353498 | 0.940724149 |
| 1.127299181 | -0.481172665 | 0.630393787 | 0.940724149 |
| 0.356754679 | -0.481113315 | 0.630435965 | 0.940724149 |
| 1.515638964 | 0.481088384 | 0.630453684 | 0.940724149 |
| 1.570386471 | -0.481078703 | 0.630460564 | 0.940724149 |
| 2.057801064 | -0.481075535 | 0.630462815 | 0.940724149 |
| 0.440817805 | 0.481039373 | 0.630488516 | 0.940724149 |
| 3.232328505 | -0.480970754 | 0.630537285 | 0.940724149 |
| 0.394149114 | -0.480969688 | 0.630538042 | 0.940724149 |
| 1.129138445 | -0.480962809 | 0.630542932 | 0.940724149 |
| 2.070918486 | 0.480882927 | 0.630599708 | 0.940742805 |
| 0.297490026 | 0.480866277 | 0.630611542 | 0.940742805 |
| 0.676900971 | 0.480822765 | 0.630642469 | 0.940742805 |
| 0.093675832 | 0.480815001 | 0.630647988 | 0.940742805 |
| 2.098691402 | -0.480687018 | 0.630738959 | 0.940762222 |
| 0.129564387 | 0.480678701 | 0.630744871 | 0.940762222 |
| 0.427841704 | 0.480670635 | 0.630750605 | 0.940762222 |
| 3.233850509 | 0.48066648 | 0.630753558 | 0.940762222 |
| 1.631446888 | -0.480505463 | 0.63086802 | 0.940787692 |
| 3.238740163 | 0.480447464 | 0.630909251 | 0.940787692 |
| 0.285041766 | -0.48042649 | 0.630924162 | 0.940787692 |
| 0.395130866 | 0.480395753 | 0.630946014 | 0.940787692 |
| 0.418748093 | -0.480309649 | 0.631007229 | 0.940787692 |
| 1.577573377 | -0.480187862 | 0.631093817 | 0.940787692 |
| 0.214618404 | -0.480179679 | 0.631099635 | 0.940787692 |

| | | | |
| --- | --- | --- | --- |
| 3.233697431 | 0.480147089 | 0.631122807 | 0.940787692 |
| 2.057157914 | 0.480094754 | 0.631160018 | 0.940787692 |
| 0.826901922 | 0.480094239 | 0.631160385 | 0.940787692 |
| 2.695415424 | -0.479970408 | 0.631248435 | 0.940787692 |
| 1.617677218 | -0.479969225 | 0.631249276 | 0.940787692 |
| 0.145243307 | 0.479840816 | 0.631340588 | 0.940787692 |
| 1.182134944 | 0.479826932 | 0.63135046 | 0.940787692 |
| 0.212300018 | 0.479782119 | 0.631382329 | 0.940787692 |
| 3.23222719 | 0.479770539 | 0.631390564 | 0.940787692 |
| 0.789375384 | -0.479765527 | 0.631394128 | 0.940787692 |
| 0.094291677 | 0.479739971 | 0.631412302 | 0.940787692 |
| 0.260687037 | 0.479716851 | 0.631428744 | 0.940787692 |
| 1.613548317 | 0.479671406 | 0.631461063 | 0.940787692 |
| 1.581837127 | 0.47965457 | 0.631473037 | 0.940787692 |
| 1.589340483 | 0.479649268 | 0.631476807 | 0.940787692 |
| 2.63469504 | -0.479610035 | 0.631504709 | 0.940787692 |
| 0.644072259 | 0.479593446 | 0.631516507 | 0.940787692 |
| 0.729261425 | -0.479579683 | 0.631526296 | 0.940787692 |
| 3.237970677 | 0.479566863 | 0.631535413 | 0.940787692 |
| 1.47023501 | -0.47956364 | 0.631537706 | 0.940787692 |
| 3.233966335 | -0.479556886 | 0.631542509 | 0.940787692 |
| 0.087050695 | -0.479555514 | 0.631543485 | 0.940787692 |
| 0.792590446 | -0.479524011 | 0.631565891 | 0.940787692 |
| 0.461940464 | -0.479514409 | 0.63157272 | 0.940787692 |
| 0.082847334 | -0.479489302 | 0.631590577 | 0.940787692 |
| 2.140653521 | 0.479486821 | 0.631592342 | 0.940787692 |
| 2.703000106 | 0.479476757 | 0.631599499 | 0.940787692 |
| 0.373071495 | 0.479459365 | 0.631611869 | 0.940787692 |
| 2.637452395 | 0.479367902 | 0.631676924 | 0.940787692 |
| 3.240619189 | -0.479360077 | 0.63168249 | 0.940787692 |
| 1.112534266 | -0.479350597 | 0.631689233 | 0.940787692 |
| 0.576870196 | 0.479348028 | 0.63169106 | 0.940787692 |
| 1.686539917 | -0.479270032 | 0.631746539 | 0.940787692 |
| 2.118670059 | -0.479237582 | 0.631769621 | 0.940787692 |
| 0.803255784 | -0.47922508 | 0.631778514 | 0.940787692 |
| 0.159541832 | 0.479215867 | 0.631785068 | 0.940787692 |
| 0.570109061 | -0.479131701 | 0.631844938 | 0.940787692 |
| 0.374535951 | 0.479123413 | 0.631850835 | 0.940787692 |
| 0.149644292 | -0.479107001 | 0.631862509 | 0.940787692 |
| 0.20275818 | -0.479106528 | 0.631862846 | 0.940787692 |
| 1.183764755 | -0.479080573 | 0.63188131 | 0.940787692 |
| 2.172273798 | 0.479006329 | 0.631934126 | 0.940805629 |
| 1.575204147 | -0.478998584 | 0.631939636 | 0.940805629 |
| 0.409973901 | -0.478966055 | 0.631962778 | 0.940805632 |
| 0.184629201 | 0.478858832 | 0.63203906 | 0.94086593 |

| | | | |
|---|---|---|---|
| 3.22953338 | -0.478821237 | 0.632065807 | 0.94086593 |
| 0.221553049 | 0.478811542 | 0.632072705 | 0.94086593 |
| 1.079056372 | -0.478778696 | 0.632096074 | 0.94086627 |
| 0.245817753 | 0.478549267 | 0.632259318 | 0.94105464 |
| 0.542466161 | 0.478526305 | 0.632275656 | 0.94105464 |
| 0.676564433 | -0.4785021 | 0.63229288 | 0.94105464 |
| 2.745010655 | 0.478458077 | 0.632324206 | 0.94105464 |
| 2.641493203 | 0.478437892 | 0.63233857 | 0.94105464 |
| 2.023231326 | 0.478337676 | 0.632409885 | 0.94105464 |
| 1.263710547 | -0.478193509 | 0.632512482 | 0.94105464 |
| 0.124094993 | -0.478127405 | 0.632559528 | 0.94105464 |
| 0.362797192 | -0.478058976 | 0.63260823 | 0.94105464 |
| 2.652004245 | 0.47803857 | 0.632622753 | 0.94105464 |
| 2.644431942 | 0.478025379 | 0.632632141 | 0.94105464 |
| 0.437538111 | -0.477949388 | 0.632686228 | 0.94105464 |
| 0.215261298 | 0.477856911 | 0.632752052 | 0.94105464 |
| 1.637429554 | 0.47782333 | 0.632775955 | 0.94105464 |
| 2.144130749 | -0.477810963 | 0.632784758 | 0.94105464 |
| 1.099578147 | -0.477798548 | 0.632793595 | 0.94105464 |
| 1.730779085 | -0.477743974 | 0.632832442 | 0.94105464 |
| 0.191322229 | -0.477730952 | 0.632841711 | 0.94105464 |
| 0.169639291 | 0.477683783 | 0.632875288 | 0.94105464 |
| 0.338868654 | 0.477666008 | 0.632887942 | 0.94105464 |
| 0.643993112 | 0.477659306 | 0.632892713 | 0.94105464 |
| 0.305711934 | -0.477647376 | 0.632901205 | 0.94105464 |
| 0.535525536 | -0.477638396 | 0.632907597 | 0.94105464 |
| 0.426678997 | 0.477635205 | 0.632909869 | 0.94105464 |
| 0.308337137 | 0.477588878 | 0.632942848 | 0.94105464 |
| 0.81538354 | -0.477548237 | 0.632971781 | 0.94105464 |
| 0.5222898 | 0.477513615 | 0.632996428 | 0.94105464 |
| 1.147604409 | 0.477487653 | 0.633014911 | 0.94105464 |
| 1.128450973 | -0.477478601 | 0.633021355 | 0.94105464 |
| 2.085178738 | -0.477474239 | 0.633024461 | 0.94105464 |
| 0.799650835 | -0.477473986 | 0.633024641 | 0.94105464 |
| 2.663680235 | -0.477445032 | 0.633045254 | 0.94105464 |
| 2.663680235 | -0.477445032 | 0.633045254 | 0.94105464 |
| 0.201340052 | -0.477444256 | 0.633045807 | 0.94105464 |
| 0.08828208 | -0.477409898 | 0.633070267 | 0.94105464 |
| 0.367676921 | -0.477334577 | 0.633123893 | 0.94105464 |
| 0.716408236 | -0.477287805 | 0.633157194 | 0.94105464 |
| 0.131448311 | 0.477285868 | 0.633158573 | 0.94105464 |
| 0.455159638 | 0.477232806 | 0.633196353 | 0.94105464 |
| 2.042142896 | -0.477174034 | 0.6332382 | 0.94105464 |
| 0.764781239 | -0.477161881 | 0.633246853 | 0.94105464 |
| 0.512222424 | 0.477157325 | 0.633250097 | 0.94105464 |

| | | | |
|---|---|---|---|
| 0.4118414 | 0.477060486 | 0.633319051 | 0.94105464 |
| 1.134380949 | 0.477041511 | 0.633332562 | 0.94105464 |
| 1.154178536 | -0.477034562 | 0.63333751 | 0.94105464 |
| 0.379496474 | -0.477034216 | 0.633337757 | 0.94105464 |
| 0.176616183 | 0.476969471 | 0.633383861 | 0.94105464 |
| 0.238090239 | 0.476965954 | 0.633386365 | 0.94105464 |
| 1.111723035 | 0.47696521 | 0.633386895 | 0.94105464 |
| 1.801843954 | 0.476962489 | 0.633388833 | 0.94105464 |
| 0.310065095 | 0.476929074 | 0.633412628 | 0.94105464 |
| 0.191127973 | 0.476910019 | 0.633426198 | 0.94105464 |
| 0.605649187 | 0.476788297 | 0.63351288 | 0.941149031 |
| 2.685347743 | -0.476730454 | 0.633554074 | 0.941175839 |
| 2.582140154 | 0.476598866 | 0.633647791 | 0.941250768 |
| 0.702230467 | 0.476578259 | 0.633662468 | 0.941250768 |
| 0.599015679 | -0.476562118 | 0.633673964 | 0.941250768 |
| 0.722638515 | -0.476527182 | 0.633698847 | 0.941253342 |
| 2.052464419 | 0.476489404 | 0.633725754 | 0.941255164 |
| 0.212806246 | -0.476460454 | 0.633746375 | 0.941255164 |
| 3.235806607 | 0.47632256 | 0.633844595 | 0.941311967 |
| 0.221651968 | 0.476302578 | 0.633858829 | 0.941311967 |
| 0.195061092 | -0.476254886 | 0.633892801 | 0.941311967 |
| 1.585202556 | -0.476252263 | 0.63389467 | 0.941311967 |
| 0.287045632 | -0.476217073 | 0.633919738 | 0.941311967 |
| 0.543437628 | -0.476211746 | 0.633923532 | 0.941311967 |
| 0.381513248 | -0.47615414 | 0.633964569 | 0.941320223 |
| 1.23645682 | -0.476108815 | 0.633996857 | 0.941320223 |
| 0.252845627 | 0.476081956 | 0.634015991 | 0.941320223 |
| 2.049612051 | -0.476073942 | 0.634021701 | 0.941320223 |
| 0.169974407 | -0.475998268 | 0.634075612 | 0.941347936 |
| 0.755558982 | 0.47596509 | 0.634099249 | 0.941347936 |
| 0.683642419 | -0.475940657 | 0.634116656 | 0.941347936 |
| 0.259338896 | 0.475917748 | 0.634132978 | 0.941347936 |
| 0.239432045 | -0.475878686 | 0.634160808 | 0.941354634 |
| 0.238219299 | -0.47584642 | 0.634183796 | 0.941354634 |
| 0.681871957 | -0.475763628 | 0.634242785 | 0.941407826 |
| 0.148457273 | 0.475614078 | 0.634349344 | 0.941514287 |
| 0.352553404 | -0.475548815 | 0.634395849 | 0.941514287 |
| 0.788458395 | 0.47553465 | 0.634405942 | 0.941514287 |
| 0.179346568 | -0.475523334 | 0.634414005 | 0.941514287 |
| 0.268189069 | 0.475484166 | 0.634441917 | 0.941514287 |
| 0.132380786 | 0.475430907 | 0.634479869 | 0.941514287 |
| 0.270692741 | -0.475418054 | 0.634489029 | 0.941514287 |
| 0.293743643 | 0.475402988 | 0.634499765 | 0.941514287 |
| 0.242677853 | 0.475308975 | 0.634566763 | 0.941568447 |
| 0.394474027 | 0.475208137 | 0.634638628 | 0.941568447 |

| | | | |
|---|---|---|---|
| 1.597894085 | 0.475199586 | 0.634644722 | 0.941568447 |
| 0.538157827 | -0.475180384 | 0.634658408 | 0.941568447 |
| 2.093917794 | -0.475075798 | 0.634732948 | 0.941568447 |
| 3.235500773 | -0.475052252 | 0.63474973 | 0.941568447 |
| 0.497095122 | 0.475045277 | 0.634754702 | 0.941568447 |
| 1.052126781 | 0.475009903 | 0.634779915 | 0.941568447 |
| 1.073427719 | 0.47498969 | 0.634794322 | 0.941568447 |
| 0.20872118 | -0.474973099 | 0.634806147 | 0.941568447 |
| 0.200339136 | 0.474951565 | 0.634821496 | 0.941568447 |
| 2.137863962 | -0.474940754 | 0.634829202 | 0.941568447 |
| 0.300900667 | -0.474919924 | 0.634844049 | 0.941568447 |
| 1.58838899 | 0.474896873 | 0.63486048 | 0.941568447 |
| 0.109229391 | -0.474840854 | 0.634900411 | 0.941593322 |
| 0.158088464 | -0.474747544 | 0.634966926 | 0.941657619 |
| 0.613087139 | 0.474651979 | 0.635035051 | 0.941659078 |
| 1.617154943 | -0.474600371 | 0.635071842 | 0.941659078 |
| 0.532778872 | -0.47459006 | 0.635079193 | 0.941659078 |
| 0.312222684 | -0.474568376 | 0.635094651 | 0.941659078 |
| 0.086071983 | 0.474558152 | 0.63510194 | 0.941659078 |
| 0.163827738 | 0.474483513 | 0.635155152 | 0.941659078 |
| 1.606921519 | -0.474462452 | 0.635170167 | 0.941659078 |
| 0.207218919 | 0.474444117 | 0.635183239 | 0.941659078 |
| 0.831114262 | -0.474411392 | 0.635206571 | 0.941659078 |
| 0.597254725 | -0.474408225 | 0.635208829 | 0.941659078 |
| 3.233237695 | -0.474388804 | 0.635222675 | 0.941659078 |
| 0.608581818 | -0.474266091 | 0.635310169 | 0.941708897 |
| 0.155095343 | 0.474263159 | 0.635312259 | 0.941708897 |
| 0.119645205 | 0.474244215 | 0.635325767 | 0.941708897 |
| 0.350099049 | -0.474126064 | 0.635410013 | 0.941717991 |
| 0.223039644 | -0.47408487 | 0.635439387 | 0.941717991 |
| 3.234234189 | -0.474073346 | 0.635447605 | 0.941717991 |
| 0.210907105 | -0.474064873 | 0.635453647 | 0.941717991 |
| 0.926238519 | 0.474060125 | 0.635457032 | 0.941717991 |
| 0.423949585 | 0.474040714 | 0.635470874 | 0.941717991 |
| 1.572809472 | -0.473945123 | 0.635539041 | 0.941784682 |
| 0.315181513 | -0.473850938 | 0.635606208 | 0.941826565 |
| 0.200903212 | -0.473840525 | 0.635613633 | 0.941826565 |
| 0.45970326 | -0.473787997 | 0.635651095 | 0.941847749 |
| 0.143703722 | 0.473613052 | 0.635775866 | 0.941943834 |
| 0.686539101 | 0.473605174 | 0.635781485 | 0.941943834 |
| 0.166158362 | -0.473599622 | 0.635785445 | 0.941943834 |
| 0.301914784 | -0.473396827 | 0.635930093 | 0.942023035 |
| 3.23712156 | 0.473363358 | 0.635953967 | 0.942023035 |
| 0.085233463 | 0.473287605 | 0.636008004 | 0.942023035 |
| 2.779807885 | 0.473265725 | 0.636023612 | 0.942023035 |

| | | | |
|---|---|---|---|
| 1.588357069 | -0.473262501 | 0.636025912 | 0.942023035 |
| 0.529786043 | 0.473256941 | 0.636029878 | 0.942023035 |
| 2.087916012 | -0.473240597 | 0.636041537 | 0.942023035 |
| 3.243381449 | -0.473237025 | 0.636044086 | 0.942023035 |
| 0.37186735 | -0.473232339 | 0.636047428 | 0.942023035 |
| 0.148663853 | -0.473117585 | 0.636129291 | 0.942039362 |
| 0.432107174 | -0.473113043 | 0.636132532 | 0.942039362 |
| 0.428158776 | 0.473075604 | 0.636159241 | 0.942039362 |
| 1.110766089 | -0.473074282 | 0.636160185 | 0.942039362 |
| 2.698359942 | 0.473018828 | 0.636199746 | 0.942039362 |
| 0.685356372 | -0.473016178 | 0.636201637 | 0.942039362 |
| 0.347282461 | -0.472989541 | 0.636220641 | 0.942039362 |
| 2.064218859 | -0.472872369 | 0.636304239 | 0.942128833 |
| 1.107265096 | -0.472738149 | 0.636400006 | 0.94221714 |
| 0.154462044 | 0.472666195 | 0.636451348 | 0.94221714 |
| 0.137937804 | -0.47263261 | 0.636475313 | 0.94221714 |
| 1.561927147 | -0.472611747 | 0.6364902 | 0.94221714 |
| 3.240103617 | 0.472605023 | 0.636494998 | 0.94221714 |
| 0.306069989 | 0.472573744 | 0.636517318 | 0.94221714 |
| 0.098102553 | -0.472539326 | 0.636541878 | 0.94221714 |
| 0.171777814 | -0.472500682 | 0.636569455 | 0.94221714 |
| 0.185055806 | -0.472496487 | 0.636572449 | 0.94221714 |
| 0.245036661 | 0.47244494 | 0.636609234 | 0.942237285 |
| 1.641703941 | 0.472216503 | 0.636772262 | 0.942433311 |
| 1.110507069 | -0.472182935 | 0.636796219 | 0.942433311 |
| 3.23835733 | 0.472150597 | 0.6368193 | 0.942433311 |
| 1.175929219 | -0.472129449 | 0.636834394 | 0.942433311 |
| 0.356085629 | -0.472088284 | 0.636863775 | 0.942442488 |
| 3.236843108 | 0.472021132 | 0.636911705 | 0.942478571 |
| 0.179189558 | 0.471988074 | 0.636935301 | 0.942478571 |
| 0.506983998 | -0.471949792 | 0.636962626 | 0.942478571 |
| 0.699269163 | 0.471770913 | 0.637090315 | 0.942478571 |
| 0.227327003 | -0.471770697 | 0.637090469 | 0.942478571 |
| 0.607215342 | 0.471712357 | 0.637132116 | 0.942478571 |
| 0.480478426 | -0.471589531 | 0.637219801 | 0.942478571 |
| 1.14704635 | 0.471534607 | 0.637259012 | 0.942478571 |
| 0.17664035 | -0.471530307 | 0.637262083 | 0.942478571 |
| 0.222562269 | -0.47150323 | 0.637281414 | 0.942478571 |
| 0.715581723 | 0.471487142 | 0.6372929 | 0.942478571 |
| 0.817773516 | -0.471479065 | 0.637298666 | 0.942478571 |
| 0.39551555 | 0.471453786 | 0.637316715 | 0.942478571 |
| 2.114314817 | -0.471447106 | 0.637321484 | 0.942478571 |
| 0.706210146 | -0.471432635 | 0.637331815 | 0.942478571 |
| 0.072951721 | -0.471416973 | 0.637342997 | 0.942478571 |
| 0.398895018 | -0.47133194 | 0.63740371 | 0.942478571 |

| | | | |
|---|---|---|---|
| 0.178973715 | -0.471299139 | 0.63742713 | 0.942478571 |
| 0.095984163 | 0.471298935 | 0.637427276 | 0.942478571 |
| 0.347107759 | -0.471253282 | 0.637459873 | 0.942478571 |
| 1.105754644 | 0.471201517 | 0.637496835 | 0.942478571 |
| 0.559918761 | 0.47118511 | 0.637508551 | 0.942478571 |
| 1.553227543 | 0.471140553 | 0.637540368 | 0.942478571 |
| 0.335956236 | -0.471139461 | 0.637541147 | 0.942478571 |
| 0.134198244 | 0.471091819 | 0.637575167 | 0.942478571 |
| 3.239192069 | 0.471084566 | 0.637580346 | 0.942478571 |
| 0.841666674 | -0.471067499 | 0.637592534 | 0.942478571 |
| 0.245519193 | 0.471049416 | 0.637605447 | 0.942478571 |
| 0.502776532 | -0.471037493 | 0.637613961 | 0.942478571 |
| 1.309081637 | -0.471037289 | 0.637614106 | 0.942478571 |
| 3.232698877 | 0.471030981 | 0.637618611 | 0.942478571 |
| 1.600942798 | 0.471015118 | 0.637629939 | 0.942478571 |
| 0.113675568 | 0.470976609 | 0.637657439 | 0.942484955 |
| 0.634038967 | 0.470940702 | 0.637683081 | 0.942488593 |
| 1.643417829 | -0.470884501 | 0.637723217 | 0.942494303 |
| 3.236687609 | 0.470870373 | 0.637733306 | 0.942494303 |
| 0.12233705 | 0.470780875 | 0.637797223 | 0.942545786 |
| 1.077969262 | -0.470756675 | 0.637814507 | 0.942545786 |
| 0.609569277 | -0.470571321 | 0.637946892 | 0.942656319 |
| 2.107297876 | 0.470556566 | 0.637957431 | 0.942656319 |
| 1.163300591 | -0.470554567 | 0.637958858 | 0.942656319 |
| 0.278714806 | 0.470452437 | 0.638031808 | 0.942706426 |
| 0.488932415 | -0.47044217 | 0.638039142 | 0.942706426 |
| 0.134140397 | 0.470350702 | 0.638104479 | 0.942768702 |
| 2.152358238 | -0.470277879 | 0.6381565 | 0.942804333 |
| 1.25914174 | -0.47025202 | 0.638174973 | 0.942804333 |
| 1.206918698 | 0.470154611 | 0.63824456 | 0.942820573 |
| 0.176423571 | -0.470142448 | 0.638253249 | 0.942820573 |
| 0.131121211 | 0.470115999 | 0.638272144 | 0.942820573 |
| 0.292541216 | -0.470106792 | 0.638278722 | 0.942820573 |
| 2.075261708 | -0.470068052 | 0.638306398 | 0.942827201 |
| 3.235703021 | -0.469992859 | 0.63836012 | 0.942849849 |
| 0.387767032 | -0.469943153 | 0.638395632 | 0.942849849 |
| 3.233712614 | -0.469912258 | 0.638417706 | 0.942849849 |
| 0.879880588 | -0.469898717 | 0.638427381 | 0.942849849 |
| 2.043178564 | 0.469884303 | 0.63843768 | 0.942849849 |
| 0.464495332 | -0.469786482 | 0.638507573 | 0.942918818 |
| 2.625589966 | -0.469634485 | 0.638616182 | 0.943044955 |
| 0.530367326 | 0.46959507 | 0.638644348 | 0.943045048 |
| 0.229318734 | -0.469564727 | 0.63866603 | 0.943045048 |
| 1.703934991 | -0.469536717 | 0.638686046 | 0.943045048 |
| 0.132956987 | 0.469504564 | 0.638709024 | 0.943045048 |

| | | | |
|---|---|---|---|
| 2.056484746 | -0.469355841 | 0.638815307 | 0.943092931 |
| 0.427104483 | -0.469280675 | 0.638869027 | 0.943092931 |
| 0.354945162 | 0.469242081 | 0.63889661 | 0.943092931 |
| 0.354945162 | 0.469242081 | 0.63889661 | 0.943092931 |
| 0.200375825 | -0.469210111 | 0.638919459 | 0.943092931 |
| 0.380483172 | 0.469170127 | 0.638948036 | 0.943092931 |
| 0.355420886 | 0.469168737 | 0.63894903 | 0.943092931 |
| 0.780547931 | -0.469166098 | 0.638950916 | 0.943092931 |
| 0.7025612 | -0.469143337 | 0.638967184 | 0.943092931 |
| 0.211038026 | 0.469125299 | 0.638980077 | 0.943092931 |
| 0.62571519 | -0.469102171 | 0.638996607 | 0.943092931 |
| 2.64575546 | 0.469012824 | 0.639060469 | 0.943152948 |
| 0.151255033 | 0.468935743 | 0.639115567 | 0.943200026 |
| 0.090970244 | -0.468842879 | 0.639181948 | 0.943263752 |
| 1.22897342 | -0.468762081 | 0.639239707 | 0.943265236 |
| 0.065145512 | 0.468722796 | 0.63926779 | 0.943265236 |
| 3.234902756 | -0.46871639 | 0.63927237 | 0.943265236 |
| 3.237150046 | 0.468695565 | 0.639287257 | 0.943265236 |
| 2.119176167 | -0.468679205 | 0.639298953 | 0.943265236 |
| 0.197962448 | -0.468575144 | 0.639373347 | 0.943340768 |
| 0.391680663 | -0.468515207 | 0.639416199 | 0.943345047 |
| 0.702290382 | -0.468465639 | 0.639451638 | 0.943345047 |
| 0.102091759 | 0.468429697 | 0.639477335 | 0.943345047 |
| 0.224207605 | -0.468359313 | 0.639527659 | 0.943345047 |
| 0.268022866 | -0.468341437 | 0.63954044 | 0.943345047 |
| 0.285021111 | -0.468257232 | 0.639600649 | 0.943345047 |
| 0.417334228 | -0.468209746 | 0.639634603 | 0.943345047 |
| 2.738094696 | 0.468188818 | 0.639649568 | 0.943345047 |
| 1.292134911 | 0.468170972 | 0.639662329 | 0.943345047 |
| 0.385383957 | 0.46814618 | 0.639680057 | 0.943345047 |
| 0.159524312 | 0.468125539 | 0.639694817 | 0.943345047 |
| 0.221945564 | -0.468117195 | 0.639700783 | 0.943345047 |
| 0.176586701 | 0.468083774 | 0.639724682 | 0.943345047 |
| 0.596948806 | -0.46807534 | 0.639730713 | 0.943345047 |
| 0.20276711 | 0.468043286 | 0.639753635 | 0.943345047 |
| 0.339471515 | 0.468038777 | 0.639756859 | 0.943345047 |
| 1.158882151 | -0.467988089 | 0.639793108 | 0.943345047 |
| 0.348004246 | 0.467983085 | 0.639796686 | 0.943345047 |
| 0.100162614 | 0.467935942 | 0.639830399 | 0.943345047 |
| 3.235078064 | -0.467922117 | 0.639840287 | 0.943345047 |
| 2.564828023 | 0.467812097 | 0.639918969 | 0.943426842 |
| 0.355860845 | 0.467684736 | 0.640010058 | 0.943487576 |
| 1.013174614 | 0.467681413 | 0.640012435 | 0.943487576 |
| 0.371414178 | 0.467636013 | 0.640044907 | 0.943487576 |
| 2.693941162 | 0.46761043 | 0.640063205 | 0.943487576 |

| | | | |
|---|---|---|---|
| 0.111003048 | 0.467579837 | 0.640085087 | 0.943487576 |
| 1.610106306 | -0.467559829 | 0.640099398 | 0.943487576 |
| 0.174909994 | -0.467454859 | 0.640174481 | 0.943496907 |
| 3.227945388 | -0.467450058 | 0.640177916 | 0.943496907 |
| 1.616566054 | -0.467425425 | 0.640195536 | 0.943496907 |
| 0.385561086 | 0.467394135 | 0.640217918 | 0.943496907 |
| 0.359889385 | 0.467364397 | 0.640239191 | 0.943496907 |
| 0.305570972 | -0.467333909 | 0.640261 | 0.943496907 |
| 1.195220269 | -0.467323889 | 0.640268167 | 0.943496907 |
| 0.615060163 | -0.467193628 | 0.640361352 | 0.943527793 |
| 3.231629195 | 0.467161145 | 0.640384591 | 0.943527793 |
| 0.529150649 | -0.467152578 | 0.640390719 | 0.943527793 |
| 0.429106601 | 0.467137822 | 0.640401276 | 0.943527793 |
| 0.621052597 | -0.467132393 | 0.64040516 | 0.943527793 |
| 2.085714354 | 0.467089921 | 0.640435545 | 0.943538369 |
| 2.689136403 | -0.467053243 | 0.640461786 | 0.943538479 |
| 1.639326276 | -0.467024943 | 0.640482032 | 0.943538479 |
| 1.181183446 | 0.466985908 | 0.64050996 | 0.943545434 |
| 0.196648051 | -0.466758446 | 0.640672709 | 0.943660109 |
| 0.484310074 | 0.466707636 | 0.640709066 | 0.943660109 |
| 3.231079865 | -0.466696425 | 0.640717088 | 0.943660109 |
| 0.21502165 | -0.466676383 | 0.640731429 | 0.943660109 |
| 0.281117063 | 0.466603832 | 0.640783345 | 0.943660109 |
| 0.158753779 | 0.46654466 | 0.640825688 | 0.943660109 |
| 2.670067343 | -0.466516373 | 0.640845931 | 0.943660109 |
| 1.379791407 | 0.466501873 | 0.640856307 | 0.943660109 |
| 0.510906397 | 0.466439062 | 0.640901257 | 0.943660109 |
| 1.148325652 | -0.466420113 | 0.640914818 | 0.943660109 |
| 0.789776944 | 0.466413459 | 0.640919579 | 0.943660109 |
| 0.56595785 | 0.466378283 | 0.640944754 | 0.943660109 |
| 0.877932383 | 0.466369801 | 0.640950824 | 0.943660109 |
| 0.336191246 | -0.466360151 | 0.64095773 | 0.943660109 |
| 0.371722954 | 0.46632238 | 0.640984762 | 0.943660109 |
| 0.575086892 | -0.466310664 | 0.640993146 | 0.943660109 |
| 0.242060764 | -0.466301294 | 0.640999853 | 0.943660109 |
| 2.735400236 | 0.466249946 | 0.641036602 | 0.943660109 |
| 2.11268926 | 0.466112586 | 0.641134915 | 0.943660109 |
| 1.188789233 | 0.46609812 | 0.641145269 | 0.943660109 |
| 0.415112874 | 0.466070775 | 0.641164841 | 0.943660109 |
| 0.168810534 | -0.466043086 | 0.641184661 | 0.943660109 |
| 1.560863006 | 0.466037656 | 0.641188547 | 0.943660109 |
| 0.570103978 | -0.466012628 | 0.641206461 | 0.943660109 |
| 0.198431483 | -0.465986183 | 0.64122539 | 0.943660109 |
| 1.133825765 | -0.46594897 | 0.641252028 | 0.943660109 |
| 1.548142796 | -0.465947554 | 0.641253041 | 0.943660109 |

| | | | |
|---|---|---|---|
| 1.352597075 | -0.465938093 | 0.641259813 | 0.943660109 |
| 2.151098521 | 0.465936593 | 0.641260887 | 0.943660109 |
| 0.303540222 | 0.465755819 | 0.641390293 | 0.943740488 |
| 0.480551967 | 0.46574198 | 0.641400199 | 0.943740488 |
| 0.194612497 | -0.465733503 | 0.641406268 | 0.943740488 |
| 0.091601077 | -0.465701466 | 0.641429203 | 0.943740488 |
| 2.71455888 | -0.465698164 | 0.641431567 | 0.943740488 |
| 1.327934703 | -0.465655207 | 0.641462319 | 0.943744096 |
| 1.671325724 | 0.465629892 | 0.641480443 | 0.943744096 |
| 2.037258328 | 0.465581013 | 0.641515436 | 0.943753036 |
| 0.644003176 | 0.465503949 | 0.64157061 | 0.943753036 |
| 2.108733398 | 0.465451143 | 0.641608417 | 0.943753036 |
| 3.235187233 | -0.465431256 | 0.641622656 | 0.943753036 |
| 2.116661953 | -0.465398923 | 0.641645806 | 0.943753036 |
| 3.236451299 | -0.465378072 | 0.641660734 | 0.943753036 |
| 1.679803399 | -0.465315436 | 0.641705583 | 0.943753036 |
| 0.270441764 | 0.465264022 | 0.641742396 | 0.943753036 |
| 0.295619384 | -0.465256673 | 0.641747658 | 0.943753036 |
| 0.392476614 | -0.465230337 | 0.641766516 | 0.943753036 |
| 0.26634748 | -0.465155758 | 0.641819918 | 0.943753036 |
| 0.77372874 | -0.465102702 | 0.641857911 | 0.943753036 |
| 0.77372874 | -0.465102702 | 0.641857911 | 0.943753036 |
| 0.77372874 | -0.465102702 | 0.641857911 | 0.943753036 |
| 0.77372874 | -0.465102702 | 0.641857911 | 0.943753036 |
| 0.77372874 | -0.465102702 | 0.641857911 | 0.943753036 |
| 1.156027174 | -0.464986815 | 0.641940899 | 0.943809972 |
| 0.23587531 | 0.464958411 | 0.64196124 | 0.943809972 |
| 0.225015325 | 0.464951381 | 0.641966274 | 0.943809972 |
| 2.653490589 | 0.464816512 | 0.642062862 | 0.94382389 |
| 0.125221239 | 0.464770111 | 0.642096094 | 0.94382389 |
| 0.370064115 | 0.464764801 | 0.642099897 | 0.94382389 |
| 2.119577176 | 0.464759304 | 0.642103834 | 0.94382389 |
| 2.754623658 | 0.464720283 | 0.642131781 | 0.94382389 |
| 2.134691868 | -0.464694239 | 0.642150434 | 0.94382389 |
| 0.797700421 | 0.464688104 | 0.642154829 | 0.94382389 |
| 3.235758917 | -0.464678858 | 0.642161451 | 0.94382389 |
| 2.678217456 | -0.464604512 | 0.6422147 | 0.943827294 |
| 1.150797077 | -0.464506566 | 0.642284856 | 0.943827294 |
| 0.252581845 | 0.464495823 | 0.642292551 | 0.943827294 |
| 0.156160635 | 0.464451069 | 0.642324609 | 0.943827294 |
| 0.36469508 | -0.464399794 | 0.642361338 | 0.943827294 |
| 0.356733531 | -0.464380414 | 0.64237522 | 0.943827294 |
| 0.473199409 | 0.464371422 | 0.642381661 | 0.943827294 |
| 1.650968215 | 0.464359494 | 0.642390205 | 0.943827294 |
| 3.227398152 | -0.464343439 | 0.642401707 | 0.943827294 |

| | | | |
|---|---|---|---|
| 0.236030051 | -0.464309017 | 0.642426365 | 0.943827294 |
| 3.232143546 | -0.464296621 | 0.642435244 | 0.943827294 |
| 0.351453046 | -0.464275455 | 0.642450407 | 0.943827294 |
| 0.17248672 | 0.464212851 | 0.642495255 | 0.943827294 |
| 0.62454131 | -0.464186942 | 0.642513816 | 0.943827294 |
| 0.133042858 | -0.464159552 | 0.642533438 | 0.943827294 |
| 0.497986117 | -0.464145417 | 0.642543564 | 0.943827294 |
| 2.134186209 | 0.464093872 | 0.642580492 | 0.943827294 |
| 2.056872774 | 0.464073626 | 0.642594997 | 0.943827294 |
| 0.311860893 | -0.464050062 | 0.642611879 | 0.943827294 |
| 0.424749082 | -0.464021987 | 0.642631993 | 0.943827294 |
| 1.562037053 | -0.463995099 | 0.642651257 | 0.943827294 |
| 1.652045585 | 0.463947446 | 0.642685399 | 0.943835641 |
| 0.413975597 | -0.463903121 | 0.642717157 | 0.943835641 |
| 0.691564762 | 0.463889966 | 0.642726582 | 0.943835641 |
| 0.314256086 | -0.46378536 | 0.642801533 | 0.943885372 |
| 1.605119756 | 0.463739954 | 0.642834068 | 0.943885372 |
| 2.774429212 | -0.463732665 | 0.642839291 | 0.943885372 |
| 0.668963885 | -0.463702215 | 0.64286111 | 0.943885372 |
| 0.207189466 | -0.463655091 | 0.642894877 | 0.943885372 |
| 0.28712336 | 0.463648305 | 0.64289974 | 0.943885372 |
| 2.080890478 | -0.4635657 | 0.642958934 | 0.94392582 |
| 0.085973677 | 0.463538799 | 0.642978211 | 0.94392582 |
| 0.619499056 | 0.463476555 | 0.643022816 | 0.94392582 |
| 0.472767519 | -0.463451274 | 0.643040933 | 0.94392582 |
| 0.152244677 | 0.463409922 | 0.643070568 | 0.94392582 |
| 0.182642198 | -0.463378883 | 0.643092812 | 0.94392582 |
| 0.077409618 | 0.463343383 | 0.643118254 | 0.94392582 |
| 2.644567517 | 0.463317106 | 0.643137087 | 0.94392582 |
| 0.470981275 | -0.46326277 | 0.643176029 | 0.94392582 |
| 0.352757089 | 0.463259601 | 0.643178299 | 0.94392582 |
| 0.833349342 | 0.463200506 | 0.643220654 | 0.94392582 |
| 0.173710711 | -0.463168602 | 0.64324352 | 0.94392582 |
| 2.641879319 | -0.46310985 | 0.64328563 | 0.94392582 |
| 0.393623774 | -0.46310218 | 0.643291127 | 0.94392582 |
| 2.070739497 | 0.46309849 | 0.643293772 | 0.94392582 |
| 0.106468776 | -0.463091546 | 0.643298749 | 0.94392582 |
| 1.624930564 | 0.463033129 | 0.643340621 | 0.943952048 |
| 0.317208963 | -0.46300056 | 0.643363966 | 0.943952048 |
| 0.212341653 | -0.462969437 | 0.643386275 | 0.943952048 |
| 3.232740011 | -0.462887944 | 0.64344469 | 0.943971827 |
| 0.279100914 | -0.46288585 | 0.643446191 | 0.943971827 |
| 3.231917435 | -0.462758543 | 0.64353745 | 0.944071646 |
| 0.279652981 | -0.462721993 | 0.643563652 | 0.944076019 |
| 0.087800093 | 0.462678255 | 0.643595007 | 0.944087953 |

| | | | |
|---|---|---|---|
| 0.11478919 | 0.462640741 | 0.643621901 | 0.944093342 |
| 2.695253543 | -0.462569857 | 0.643672719 | 0.944109503 |
| 3.237262597 | -0.462535483 | 0.643697363 | 0.944109503 |
| 1.116014636 | -0.462528205 | 0.643702581 | 0.944109503 |
| 0.142222359 | 0.462445269 | 0.643762043 | 0.944162655 |
| 2.130283526 | 0.462339974 | 0.643837538 | 0.944180934 |
| 0.33715545 | 0.46224427 | 0.64390616 | 0.944180934 |
| 2.751481802 | 0.462240618 | 0.643908779 | 0.944180934 |
| 1.094587587 | -0.462215026 | 0.643927129 | 0.944180934 |
| 0.611632626 | -0.462204646 | 0.643934572 | 0.944180934 |
| 0.427657504 | -0.462145649 | 0.643976876 | 0.944180934 |
| 0.84011163 | -0.462112231 | 0.644000839 | 0.944180934 |
| 0.353383275 | 0.462083415 | 0.644021503 | 0.944180934 |
| 1.598771906 | 0.462070033 | 0.644031099 | 0.944180934 |
| 0.354798766 | 0.462056478 | 0.64404082 | 0.944180934 |
| 0.383751949 | -0.461990711 | 0.644087981 | 0.944180934 |
| 0.366036807 | -0.461981025 | 0.644094928 | 0.944180934 |
| 2.665030076 | 0.461967529 | 0.644104607 | 0.944180934 |
| 0.618620074 | 0.461957533 | 0.644111775 | 0.944180934 |
| 0.305791875 | 0.461936165 | 0.644127098 | 0.944180934 |
| 0.321026993 | -0.461909717 | 0.644146066 | 0.944180934 |
| 3.235885698 | 0.461731625 | 0.644273789 | 0.944334104 |
| 1.1800993 | -0.461610517 | 0.644360651 | 0.944427374 |
| 0.578933229 | -0.461572821 | 0.644387689 | 0.944432957 |
| 2.107170932 | 0.461488767 | 0.644447979 | 0.944471803 |
| 2.062618283 | 0.461405019 | 0.644508052 | 0.944471803 |
| 2.672612139 | -0.461395784 | 0.644514676 | 0.944471803 |
| 0.228616213 | 0.461336766 | 0.644557011 | 0.944471803 |
| 0.120446364 | -0.46130383 | 0.644580637 | 0.944471803 |
| 0.117719984 | -0.461216936 | 0.644642972 | 0.944471803 |
| 0.808469108 | 0.461215398 | 0.644644075 | 0.944471803 |
| 1.040824849 | 0.461136558 | 0.644700635 | 0.944471803 |
| 0.289908008 | 0.461111707 | 0.644718463 | 0.944471803 |
| 2.018865097 | -0.461105296 | 0.644723062 | 0.944471803 |
| 0.701199756 | 0.461102182 | 0.644725296 | 0.944471803 |
| 0.419560919 | -0.461096406 | 0.64472944 | 0.944471803 |
| 2.631892983 | -0.461023231 | 0.644781938 | 0.944471803 |
| 0.272485563 | -0.460991853 | 0.64480445 | 0.944471803 |
| 0.297295575 | -0.4609364 | 0.644844236 | 0.944471803 |
| 0.417359026 | 0.460851061 | 0.644905465 | 0.944471803 |
| 0.364017468 | 0.460829927 | 0.644920629 | 0.944471803 |
| 1.554981853 | 0.46077876 | 0.644957342 | 0.944471803 |
| 0.172175347 | 0.460729229 | 0.644992882 | 0.944471803 |
| 0.548436528 | 0.460705804 | 0.64500969 | 0.944471803 |
| 1.191421031 | -0.460684419 | 0.645025035 | 0.944471803 |

| | | | |
|---|---|---|---|
| 0.571492337 | -0.460619548 | 0.645071584 | 0.944471803 |
| 0.55616385 | 0.460598337 | 0.645086805 | 0.944471803 |
| 0.310168995 | -0.460561155 | 0.645113486 | 0.944471803 |
| 1.172986601 | 0.46054243 | 0.645126923 | 0.944471803 |
| 1.646330628 | -0.460522467 | 0.645141249 | 0.944471803 |
| 0.532246146 | -0.460517641 | 0.645144712 | 0.944471803 |
| 1.02095624 | 0.460491142 | 0.645163728 | 0.944471803 |
| 1.008235251 | -0.460480047 | 0.64517169 | 0.944471803 |
| 0.332941158 | -0.460471056 | 0.645178142 | 0.944471803 |
| 0.645551518 | 0.460450925 | 0.645192589 | 0.944471803 |
| 1.577616862 | -0.460435516 | 0.645203647 | 0.944471803 |
| 0.171811145 | -0.460434108 | 0.645204657 | 0.944471803 |
| 0.540858742 | 0.460410272 | 0.645221763 | 0.944471803 |
| 0.40372178 | 0.460398574 | 0.645230158 | 0.944471803 |
| 2.707648518 | -0.460359882 | 0.645257926 | 0.944471803 |
| 3.232708191 | -0.460337914 | 0.645273691 | 0.944471803 |
| 0.175822355 | 0.460289802 | 0.64530822 | 0.94448834 |
| 0.16940059 | 0.460207712 | 0.645367136 | 0.944540569 |
| 0.080190397 | -0.460149491 | 0.645408923 | 0.944567725 |
| 1.459713211 | -0.460108855 | 0.645438088 | 0.944573994 |
| 0.336513558 | -0.460078786 | 0.64545967 | 0.944573994 |
| 1.631308391 | -0.460039764 | 0.645487679 | 0.944580984 |
| 0.181210415 | -0.459962835 | 0.645542897 | 0.944627789 |
| 0.080163272 | -0.459910111 | 0.645580742 | 0.94464917 |
| 0.12785767 | -0.459837866 | 0.645632601 | 0.944691053 |
| 0.15929924 | -0.459797565 | 0.645661531 | 0.944699386 |
| 2.645379812 | -0.459731964 | 0.645708624 | 0.944711192 |
| 0.270503217 | 0.459707024 | 0.645726527 | 0.944711192 |
| 2.023302811 | 0.459659663 | 0.645760527 | 0.944711192 |
| 0.619348066 | -0.459656856 | 0.645762542 | 0.944711192 |
| 3.238443483 | 0.459571931 | 0.64582351 | 0.944742667 |
| 0.829215967 | 0.459562153 | 0.64583053 | 0.944742667 |
| 2.621085851 | 0.459272486 | 0.646038503 | 0.944810056 |
| 0.346156203 | -0.459217375 | 0.646078075 | 0.944810056 |
| 0.105562369 | 0.459142809 | 0.646131617 | 0.944810056 |
| 0.401876377 | -0.459133234 | 0.646138492 | 0.944810056 |
| 0.287540944 | 0.45912659 | 0.646143263 | 0.944810056 |
| 2.093098783 | 0.45911684 | 0.646150264 | 0.944810056 |
| 0.254763743 | 0.459107348 | 0.64615708 | 0.944810056 |
| 0.153427811 | -0.459077813 | 0.646178289 | 0.944810056 |
| 1.013364185 | -0.459034475 | 0.646209409 | 0.944810056 |
| 1.635091571 | -0.458896137 | 0.646308753 | 0.944810056 |
| 0.665739117 | -0.458849104 | 0.64634253 | 0.944810056 |
| 1.139089741 | 0.458832618 | 0.646354369 | 0.944810056 |
| 0.348806879 | -0.458824738 | 0.646360029 | 0.944810056 |

| | | | |
|---|---|---|---|
| 0.391282258 | -0.458816822 | 0.646365713 | 0.944810056 |
| 0.340333325 | -0.458762502 | 0.646404725 | 0.944810056 |
| 0.181950925 | 0.458669845 | 0.646471272 | 0.944810056 |
| 3.240764369 | 0.458570578 | 0.646542569 | 0.944810056 |
| 0.438144295 | 0.458556182 | 0.646552909 | 0.944810056 |
| 1.6247222 | 0.458548329 | 0.646558549 | 0.944810056 |
| 2.704632765 | -0.45852565 | 0.646574839 | 0.944810056 |
| 3.228237875 | 0.458476383 | 0.646610226 | 0.944810056 |
| 3.235336066 | -0.458469528 | 0.64661515 | 0.944810056 |
| 2.666351607 | 0.458457069 | 0.646624099 | 0.944810056 |
| 0.686415601 | 0.458385399 | 0.64667558 | 0.944810056 |
| 0.642777566 | -0.458372263 | 0.646685016 | 0.944810056 |
| 0.299634343 | -0.458364386 | 0.646690674 | 0.944810056 |
| 0.124787244 | 0.458343537 | 0.64670565 | 0.944810056 |
| 1.076221954 | -0.458309344 | 0.646730212 | 0.944810056 |
| 2.043788625 | 0.458279507 | 0.646751645 | 0.944810056 |
| 0.450751906 | 0.458272003 | 0.646757036 | 0.944810056 |
| 1.259841608 | 0.458245294 | 0.646776222 | 0.944810056 |
| 0.1163095 | 0.458195247 | 0.646812174 | 0.944810056 |
| 1.105669845 | 0.458192196 | 0.646814366 | 0.944810056 |
| 0.473475691 | 0.458170093 | 0.646830244 | 0.944810056 |
| 0.066695073 | 0.458160569 | 0.646837086 | 0.944810056 |
| 3.22836386 | -0.458135252 | 0.646855274 | 0.944810056 |
| 1.032976215 | 0.45812647 | 0.646861583 | 0.944810056 |
| 0.128215012 | 0.458121384 | 0.646865237 | 0.944810056 |
| 2.059818734 | 0.458112945 | 0.646871299 | 0.944810056 |
| 1.155900232 | -0.458077731 | 0.646896597 | 0.944810056 |
| 0.66216139 | -0.457998402 | 0.64695359 | 0.944810056 |
| 0.236386508 | -0.457998268 | 0.646953685 | 0.944810056 |
| 0.278380999 | 0.457997457 | 0.646954268 | 0.944810056 |
| 0.694448911 | -0.457955945 | 0.646984092 | 0.944810056 |
| 1.647587058 | 0.457949194 | 0.646988943 | 0.944810056 |
| 0.566599217 | 0.457934775 | 0.646999302 | 0.944810056 |
| 0.261751648 | -0.457933066 | 0.64700053 | 0.944810056 |
| 0.582484487 | -0.457932851 | 0.647000685 | 0.944810056 |
| 0.099209533 | -0.45790323 | 0.647021966 | 0.944810056 |
| 0.216995986 | 0.457880119 | 0.647038571 | 0.944810056 |
| 0.096223493 | 0.457799619 | 0.64709641 | 0.944810056 |
| 1.599538208 | 0.45779478 | 0.647099886 | 0.944810056 |
| 3.23291286 | -0.457783194 | 0.647108211 | 0.944810056 |
| 0.556460103 | -0.45773481 | 0.647142976 | 0.944826885 |
| 2.119696161 | -0.45768664 | 0.647177588 | 0.94484349 |
| 0.332277644 | -0.457640361 | 0.647210842 | 0.944850618 |
| 2.013467613 | 0.457610939 | 0.647231983 | 0.944850618 |
| 0.347411462 | 0.45755702 | 0.647270728 | 0.944850618 |

| | | | |
| --- | --- | --- | --- |
| 1.532685198 | -0.45753218 | 0.647288578 | 0.944850618 |
| 1.073397685 | 0.457518143 | 0.647298665 | 0.944850618 |
| 0.184802902 | 0.457476401 | 0.64732866 | 0.94486048 |
| 0.420761612 | -0.457354922 | 0.647415959 | 0.94495398 |
| 0.372251706 | -0.457319557 | 0.647441375 | 0.944957154 |
| 0.710601764 | -0.457286941 | 0.647464815 | 0.944957443 |
| 0.708394583 | 0.457229201 | 0.647506312 | 0.944984085 |
| 0.915218643 | 0.457174377 | 0.647545714 | 0.945007669 |
| 0.047964839 | 0.456939777 | 0.647714332 | 0.945219817 |
| 0.674126052 | -0.456824097 | 0.647797484 | 0.945239439 |
| 0.629240817 | 0.456790879 | 0.647821362 | 0.945239439 |
| 0.225219634 | -0.456754591 | 0.647847447 | 0.945239439 |
| 3.236626653 | -0.456735474 | 0.64786119 | 0.945239439 |
| 1.104280259 | 0.456710799 | 0.647878928 | 0.945239439 |
| 1.650840901 | 0.456597315 | 0.64796051 | 0.945239439 |
| 1.576173901 | 0.45659353 | 0.647963231 | 0.945239439 |
| 0.579159203 | -0.456569306 | 0.647980645 | 0.945239439 |
| 1.504619151 | -0.456539158 | 0.648002319 | 0.945239439 |
| 0.665276231 | -0.45651826 | 0.648017343 | 0.945239439 |
| 3.234034254 | 0.456485914 | 0.648040598 | 0.945239439 |
| 0.155912935 | -0.456426535 | 0.648083288 | 0.945239439 |
| 0.371141478 | -0.456407928 | 0.648096666 | 0.945239439 |
| 1.661849739 | 0.456356099 | 0.648133929 | 0.945239439 |
| 1.585988871 | -0.45635527 | 0.648134525 | 0.945239439 |
| 1.244530306 | -0.456331529 | 0.648151595 | 0.945239439 |
| 0.574793281 | -0.456283336 | 0.648186245 | 0.945239439 |
| 2.135173685 | 0.456276523 | 0.648191144 | 0.945239439 |
| 0.412195987 | -0.456248661 | 0.648211177 | 0.945239439 |
| 1.077111805 | 0.456230379 | 0.648224322 | 0.945239439 |
| 0.257665847 | -0.45621285 | 0.648236926 | 0.945239439 |
| 0.160495467 | 0.456174839 | 0.648264257 | 0.945239439 |
| 0.148717124 | 0.456150698 | 0.648281615 | 0.945239439 |
| 3.237813032 | -0.456118508 | 0.648304762 | 0.945239439 |
| 1.054002104 | -0.455974239 | 0.648408503 | 0.945239439 |
| 0.603637562 | 0.455946512 | 0.648428441 | 0.945239439 |
| 1.350359238 | -0.455925389 | 0.648443632 | 0.945239439 |
| 2.591175099 | 0.455880941 | 0.648475596 | 0.945239439 |
| 1.632470663 | 0.455862926 | 0.648488551 | 0.945239439 |
| 0.421549054 | 0.455859179 | 0.648491245 | 0.945239439 |
| 3.23246068 | -0.45585108 | 0.648497069 | 0.945239439 |
| 0.581209184 | -0.455840749 | 0.6485045 | 0.945239439 |
| 2.0854344 | 0.455836141 | 0.648507813 | 0.945239439 |
| 0.665973002 | -0.455798218 | 0.648535085 | 0.945239439 |
| 2.690311646 | -0.455789331 | 0.648541477 | 0.945239439 |
| 0.661306982 | -0.455707068 | 0.648600639 | 0.945291779 |

| | | | |
|---|---|---|---|
| 0.907813483 | 0.45562557 | 0.648659253 | 0.945297743 |
| 0.710381759 | -0.455620781 | 0.648662697 | 0.945297743 |
| 0.485910295 | -0.455577239 | 0.648694014 | 0.945297743 |
| 0.217433314 | 0.455571531 | 0.648698119 | 0.945297743 |
| 3.237694562 | 0.455535852 | 0.648723781 | 0.945297743 |
| 1.053064217 | 0.45550742 | 0.648744231 | 0.945297743 |
| 0.112018663 | -0.455461558 | 0.648777217 | 0.94531193 |
| 1.235675257 | -0.455333077 | 0.648869633 | 0.945346891 |
| 0.184461216 | 0.455319773 | 0.648879203 | 0.945346891 |
| 1.132129463 | -0.455278221 | 0.648909093 | 0.945346891 |
| 0.371783062 | -0.455220343 | 0.648950726 | 0.945346891 |
| 2.039606944 | -0.455178849 | 0.648980576 | 0.945346891 |
| 0.23710834 | 0.455171838 | 0.648985619 | 0.945346891 |
| 1.141536412 | 0.455139998 | 0.649008524 | 0.945346891 |
| 3.23390983 | 0.455132526 | 0.649013899 | 0.945346891 |
| 0.944335191 | 0.455126982 | 0.649017888 | 0.945346891 |
| 1.344426452 | 0.45503638 | 0.649083066 | 0.945346891 |
| 0.070767559 | 0.45503484 | 0.649084174 | 0.945346891 |
| 0.236633934 | -0.454921048 | 0.64916604 | 0.945346891 |
| 0.747585911 | 0.454899233 | 0.649181735 | 0.945346891 |
| 0.76466185 | -0.454892511 | 0.649186571 | 0.945346891 |
| 1.168102109 | -0.454883347 | 0.649193164 | 0.945346891 |
| 1.630788087 | -0.454880694 | 0.649195073 | 0.945346891 |
| 2.153390431 | 0.454878736 | 0.649196482 | 0.945346891 |
| 0.492284723 | 0.454824454 | 0.649235536 | 0.945346939 |
| 2.637248714 | 0.454786164 | 0.649263085 | 0.945346939 |
| 1.112074409 | 0.45478174 | 0.649266268 | 0.945346939 |
| 0.122210148 | 0.454733137 | 0.649301238 | 0.945359114 |
| 1.117562154 | -0.454689039 | 0.649332968 | 0.945359114 |
| 0.473243006 | 0.454673172 | 0.649344385 | 0.945359114 |
| 0.133646157 | -0.454635888 | 0.649371212 | 0.94536432 |
| 0.759829161 | 0.45456653 | 0.649421118 | 0.945403123 |
| 0.288339358 | -0.454503828 | 0.649466238 | 0.945411455 |
| 0.128671874 | 0.454432438 | 0.64951761 | 0.945411455 |
| 2.706433646 | -0.454421351 | 0.649525588 | 0.945411455 |
| 3.230939648 | -0.454401993 | 0.649539518 | 0.945411455 |
| 0.233536466 | 0.454373015 | 0.649560371 | 0.945411455 |
| 0.120636425 | -0.454364696 | 0.649566358 | 0.945411455 |
| 2.067228357 | -0.454273726 | 0.649631824 | 0.945472892 |
| 0.287873735 | 0.454148211 | 0.649722155 | 0.945531434 |
| 2.722216828 | 0.454134824 | 0.64973179 | 0.945531434 |
| 1.575311908 | 0.45410703 | 0.649751793 | 0.945531434 |
| 0.128940008 | 0.454072505 | 0.649776642 | 0.945531434 |
| 0.508462176 | -0.45405627 | 0.649788327 | 0.945531434 |
| 0.50156007 | -0.454016419 | 0.649817009 | 0.94553933 |

| | | | |
|---|---|---|---|
| 1.158982954 | 0.453977127 | 0.64984529 | 0.945546641 |
| 0.267619693 | -0.453820326 | 0.649958153 | 0.945580139 |
| 1.270767657 | 0.453817775 | 0.649959989 | 0.945580139 |
| 0.315214584 | 0.453784325 | 0.649984067 | 0.945580139 |
| 1.155402568 | 0.453776263 | 0.64998987 | 0.945580139 |
| 0.377554396 | 0.453766386 | 0.64999698 | 0.945580139 |
| 2.073035654 | -0.453737223 | 0.650017972 | 0.945580139 |
| 0.091295995 | 0.453688344 | 0.650053158 | 0.945580139 |
| 3.228495347 | 0.453686663 | 0.650054367 | 0.945580139 |
| 0.091952452 | -0.453595771 | 0.650119798 | 0.945627976 |
| 0.180474008 | 0.453576362 | 0.65013377 | 0.945627976 |
| 0.348972262 | -0.453523469 | 0.650171847 | 0.94564953 |
| 0.074566964 | -0.453430247 | 0.65023896 | 0.945683275 |
| 3.230546442 | -0.453399336 | 0.650261214 | 0.945683275 |
| 0.11062612 | 0.453394319 | 0.650264827 | 0.945683275 |
| 0.27864422 | 0.453345222 | 0.650300174 | 0.945700854 |
| 0.429043671 | -0.453272911 | 0.650352237 | 0.945733587 |
| 3.236236499 | 0.453249345 | 0.650369204 | 0.945733587 |
| 0.338435471 | -0.453182688 | 0.650417197 | 0.945769551 |
| 1.561427085 | -0.453148354 | 0.650441919 | 0.945771674 |
| 3.232724008 | -0.45306353 | 0.650502995 | 0.945826656 |
| 0.405179576 | -0.453013999 | 0.650538661 | 0.945839858 |
| 0.38123537 | -0.452986306 | 0.650558602 | 0.945839858 |
| 0.139170689 | -0.452918174 | 0.650607664 | 0.945843125 |
| 2.045825104 | -0.452913522 | 0.650611014 | 0.945843125 |
| 2.121152561 | 0.45288187 | 0.650633807 | 0.945843125 |
| 2.130194377 | -0.452853963 | 0.650653903 | 0.945843125 |
| 0.806322617 | 0.452816431 | 0.650680931 | 0.945848599 |
| 2.669162794 | -0.452656449 | 0.650796144 | 0.945861586 |
| 1.573367082 | 0.452625733 | 0.650818266 | 0.945861586 |
| 0.294640439 | -0.45258258 | 0.650849345 | 0.945861586 |
| 1.588856358 | -0.452578049 | 0.650852608 | 0.945861586 |
| 1.627604732 | -0.452576144 | 0.65085398 | 0.945861586 |
| 1.56816756 | -0.452535258 | 0.650883427 | 0.945861586 |
| 0.587784314 | 0.452526163 | 0.650889978 | 0.945861586 |
| 1.143328351 | -0.452462985 | 0.650935481 | 0.945861586 |
| 2.097770447 | 0.452441595 | 0.650950887 | 0.945861586 |
| 0.18496472 | -0.452421501 | 0.65096536 | 0.945861586 |
| 2.622163431 | 0.452384053 | 0.650992333 | 0.945861586 |
| 0.066254486 | -0.45236728 | 0.651004414 | 0.945861586 |
| 3.233438839 | 0.452333993 | 0.65102839 | 0.945861586 |
| 0.30440588 | -0.452324132 | 0.651035493 | 0.945861586 |
| 0.5258 | -0.452276769 | 0.651069609 | 0.945861586 |
| 0.62910904 | 0.452244109 | 0.651093135 | 0.945861586 |
| 3.229595898 | -0.452225137 | 0.651106801 | 0.945861586 |

| | | | |
|---|---|---|---|
| 0.359142616 | -0.452222619 | 0.651108615 | 0.945861586 |
| 0.78685801 | 0.452079334 | 0.651211831 | 0.945977728 |
| 0.491373138 | 0.451966668 | 0.651292995 | 0.946053095 |
| 0.150230475 | 0.451893163 | 0.65134595 | 0.946053095 |
| 1.114886289 | 0.45185009 | 0.651376982 | 0.946053095 |
| 0.23215078 | 0.451811917 | 0.651404484 | 0.946053095 |
| 1.6663614 | 0.451810908 | 0.651405211 | 0.946053095 |
| 2.123837746 | -0.451785623 | 0.651423428 | 0.946053095 |
| 2.13257631 | -0.451755106 | 0.651445414 | 0.946053095 |
| 0.096313402 | 0.451723235 | 0.651468377 | 0.946053095 |
| 0.302647448 | 0.451716638 | 0.651473131 | 0.946053095 |
| 0.253703316 | 0.451669655 | 0.651506982 | 0.946053641 |
| 0.417378865 | 0.451600746 | 0.651556632 | 0.946053641 |
| 2.073347203 | -0.451568212 | 0.651580075 | 0.946053641 |
| 0.315828615 | 0.451536163 | 0.651603167 | 0.946053641 |
| 0.127649012 | -0.451494721 | 0.651633029 | 0.946053641 |
| 0.270538611 | -0.451439145 | 0.651673076 | 0.946053641 |
| 0.237098254 | 0.451420199 | 0.651686728 | 0.946053641 |
| 0.333221202 | -0.451383988 | 0.651712822 | 0.946053641 |
| 0.157078283 | -0.451335528 | 0.651747742 | 0.946053641 |
| 2.751994964 | 0.451323 | 0.651756771 | 0.946053641 |
| 0.220324953 | -0.451322288 | 0.651757284 | 0.946053641 |
| 1.599470981 | 0.451307774 | 0.651767742 | 0.946053641 |
| 2.050506625 | -0.451296318 | 0.651775998 | 0.946053641 |
| 0.237686524 | -0.451240622 | 0.651816135 | 0.946078125 |
| 3.233969803 | -0.451201833 | 0.651844089 | 0.946084924 |
| 1.66151062 | 0.451098984 | 0.65191821 | 0.946145642 |
| 0.570592839 | -0.450985483 | 0.652000012 | 0.946145642 |
| 0.172524498 | -0.45097489 | 0.652007646 | 0.946145642 |
| 0.122004211 | 0.450936155 | 0.652035564 | 0.946145642 |
| 0.292222946 | 0.45092086 | 0.652046588 | 0.946145642 |
| 0.108113257 | -0.450902544 | 0.65205979 | 0.946145642 |
| 0.395986486 | -0.450860531 | 0.652090071 | 0.946145642 |
| 0.576707084 | 0.450844407 | 0.652101693 | 0.946145642 |
| 2.17102968 | -0.450827763 | 0.65211369 | 0.946145642 |
| 1.350440177 | -0.450820907 | 0.652118632 | 0.946145642 |
| 0.114069723 | -0.450784729 | 0.652144708 | 0.946149713 |
| 3.231222271 | -0.450726431 | 0.65218673 | 0.946150724 |
| 0.492315081 | -0.450641757 | 0.652247766 | 0.946150724 |
| 3.231372571 | -0.450623426 | 0.65226098 | 0.946150724 |
| 0.343685201 | 0.450578967 | 0.652293029 | 0.946150724 |
| 2.61840471 | 0.450553622 | 0.652311299 | 0.946150724 |
| 1.095246181 | 0.450537329 | 0.652323045 | 0.946150724 |
| 2.675391432 | -0.450518833 | 0.652336378 | 0.946150724 |
| 0.278638574 | 0.450480006 | 0.652364368 | 0.946150724 |

| | | | |
|---|---|---|---|
| 1.030680922 | -0.450476966 | 0.652366559 | 0.946150724 |
| 1.279569006 | -0.450460937 | 0.652378115 | 0.946150724 |
| 0.572681608 | 0.450406352 | 0.652417466 | 0.946158159 |
| 0.417069457 | 0.450389265 | 0.652429784 | 0.946158159 |
| 2.660527102 | 0.450306857 | 0.652489195 | 0.946210568 |
| 0.384454721 | 0.450253694 | 0.652527524 | 0.946232401 |
| 1.389150261 | -0.450189598 | 0.652573736 | 0.946264002 |
| 0.631696878 | 0.450150682 | 0.652601795 | 0.946264002 |
| 3.227973002 | -0.450096335 | 0.652640979 | 0.946264002 |
| 0.43392034 | 0.450070982 | 0.652659259 | 0.946264002 |
| 0.628104288 | 0.450062071 | 0.652665685 | 0.946264002 |
| 0.308190238 | -0.449858236 | 0.652812664 | 0.946421171 |
| 0.230080783 | 0.449847169 | 0.652820644 | 0.946421171 |
| 1.474672975 | 0.449729432 | 0.652905546 | 0.946490779 |
| 2.107038689 | 0.449716023 | 0.652915217 | 0.946490779 |
| 0.385054003 | 0.449663731 | 0.652952927 | 0.946491261 |
| 0.292359942 | 0.449647878 | 0.652964359 | 0.946491261 |
| 0.171143821 | -0.449618721 | 0.652985387 | 0.946491261 |
| 0.979423523 | 0.449580122 | 0.653013224 | 0.946497866 |
| 0.43030022 | -0.449459953 | 0.653099891 | 0.94652959 |
| 0.139979654 | -0.449442091 | 0.653112773 | 0.94652959 |
| 2.032049334 | 0.449424881 | 0.653125186 | 0.94652959 |
| 0.148789003 | 0.449322084 | 0.653199329 | 0.94652959 |
| 0.336553333 | -0.449318033 | 0.653202251 | 0.94652959 |
| 0.634744429 | -0.449307032 | 0.653210186 | 0.94652959 |
| 0.320931577 | -0.449295347 | 0.653218614 | 0.94652959 |
| 0.611088716 | 0.44925423 | 0.653248271 | 0.94652959 |
| 0.320953111 | -0.449234022 | 0.653262847 | 0.94652959 |
| 1.684321066 | 0.449206322 | 0.653282827 | 0.94652959 |
| 2.028225261 | 0.449194723 | 0.653291194 | 0.94652959 |
| 0.819268914 | 0.449134332 | 0.653334756 | 0.946558974 |
| 0.152915722 | 0.449020695 | 0.653416728 | 0.946625766 |
| 2.130214016 | -0.44900587 | 0.653427422 | 0.946625766 |
| 3.239861344 | 0.448945849 | 0.65347072 | 0.946625815 |
| 1.788992874 | 0.448941274 | 0.653474021 | 0.946625815 |
| 0.473462543 | 0.448902257 | 0.653502168 | 0.946632861 |
| 0.478915129 | -0.44886222 | 0.653531051 | 0.946640973 |
| 0.189202085 | -0.448745957 | 0.653614928 | 0.946703079 |
| 0.071279514 | -0.448716095 | 0.653636473 | 0.946703079 |
| 0.346416759 | -0.448685683 | 0.653658414 | 0.946703079 |
| 0.302106825 | -0.448627258 | 0.653700567 | 0.946703079 |
| 2.615628108 | 0.448620844 | 0.653705194 | 0.946703079 |
| 0.209552165 | -0.448577726 | 0.653736305 | 0.946703079 |
| 0.522228271 | -0.448560704 | 0.653748587 | 0.946703079 |
| 0.204671203 | 0.448512947 | 0.653783044 | 0.946703079 |

| | | | |
|---|---|---|---|
| 0.315249576 | 0.44848267 | 0.653804891 | 0.946703079 |
| 0.329898223 | 0.448466605 | 0.653816482 | 0.946703079 |
| 2.628447828 | 0.448368504 | 0.653887269 | 0.946703079 |
| 2.093633901 | 0.448329184 | 0.653915642 | 0.946703079 |
| 2.016033112 | -0.448321521 | 0.653921171 | 0.946703079 |
| 2.051155867 | 0.448278971 | 0.653951875 | 0.946703079 |
| 0.475046296 | 0.448278153 | 0.653952466 | 0.946703079 |
| 0.1000919 | -0.448268578 | 0.653959375 | 0.946703079 |
| 3.229174695 | -0.448254181 | 0.653969764 | 0.946703079 |
| 0.744774618 | -0.448181059 | 0.654022531 | 0.946745757 |
| 1.677349642 | -0.44811137 | 0.654072823 | 0.946776233 |
| 0.413395875 | -0.44808366 | 0.65409282 | 0.946776233 |
| 0.396607885 | -0.448055083 | 0.654113444 | 0.946776233 |
| 0.392341593 | -0.448012083 | 0.654144476 | 0.946787445 |
| 0.70428205 | 0.447963534 | 0.654179514 | 0.946804109 |
| 3.236720954 | 0.447929458 | 0.654204108 | 0.946804109 |
| 0.400896404 | -0.447894081 | 0.65422964 | 0.946804109 |
| 0.320055186 | -0.447808737 | 0.654291237 | 0.946804109 |
| 0.473722322 | 0.447775917 | 0.654314926 | 0.946804109 |
| 1.606859519 | 0.447757154 | 0.654328469 | 0.946804109 |
| 0.820557783 | -0.447740668 | 0.654340368 | 0.946804109 |
| 2.086786302 | -0.447726565 | 0.654350547 | 0.946804109 |
| 0.25539634 | -0.447626957 | 0.654422445 | 0.946804109 |
| 2.671311037 | -0.447521633 | 0.654498472 | 0.946804109 |
| 1.255652659 | -0.447520257 | 0.654499465 | 0.946804109 |
| 0.41450725 | 0.447485615 | 0.654524472 | 0.946804109 |
| 0.312323846 | -0.447480399 | 0.654528237 | 0.946804109 |
| 0.4954991 | 0.4474433 | 0.654555018 | 0.946804109 |
| 2.654085238 | -0.447433776 | 0.654561893 | 0.946804109 |
| 0.65793756 | -0.447408131 | 0.654580406 | 0.946804109 |
| 2.659170818 | -0.4474024 | 0.654584544 | 0.946804109 |
| 1.17544966 | 0.447366578 | 0.654610403 | 0.946804109 |
| 1.687750788 | -0.447357809 | 0.654616734 | 0.946804109 |
| 0.330269506 | 0.447326212 | 0.654639544 | 0.946804109 |
| 1.70691694 | 0.447313781 | 0.654648518 | 0.946804109 |
| 1.607429868 | 0.447277952 | 0.654674384 | 0.946804109 |
| 0.12175587 | -0.447238123 | 0.654703139 | 0.946804109 |
| 0.163112416 | 0.447221861 | 0.654714878 | 0.946804109 |
| 0.463786122 | 0.447176112 | 0.654747908 | 0.946818197 |
| 2.033202646 | 0.447111136 | 0.654794819 | 0.946852358 |
| 3.236272941 | 0.446994419 | 0.654879089 | 0.946940537 |
| 0.657105137 | 0.4469542 | 0.654908129 | 0.94694885 |
| 1.63832297 | 0.446861285 | 0.654975219 | 0.947012178 |
| 0.162782028 | 0.446773086 | 0.655038906 | 0.947070582 |
| 0.330346618 | -0.446735792 | 0.655065836 | 0.947075839 |

| | | | |
|---|---|---|---|
| 0.472243522 | 0.446679367 | 0.655106581 | 0.94710107 |
| 0.152263616 | -0.446610174 | 0.655156548 | 0.94713963 |
| 1.618377503 | -0.446536312 | 0.655209889 | 0.947183064 |
| 0.199897676 | 0.44644542 | 0.65527553 | 0.947226495 |
| 0.093718593 | -0.446430192 | 0.655286528 | 0.947226495 |
| 3.233915444 | -0.446369693 | 0.655330221 | 0.947255977 |
| 3.228578229 | 0.446283671 | 0.65539235 | 0.947258225 |
| 0.413170631 | -0.446266354 | 0.655404857 | 0.947258225 |
| 1.126283009 | -0.446250299 | 0.655416453 | 0.947258225 |
| 1.681945278 | 0.446211999 | 0.655444117 | 0.947258225 |
| 0.283353294 | 0.446206252 | 0.655448267 | 0.947258225 |
| 3.234167835 | 0.446098881 | 0.655525821 | 0.94727964 |
| 0.125416128 | -0.446050577 | 0.655560712 | 0.94727964 |
| 0.620061314 | -0.446011526 | 0.65558892 | 0.94727964 |
| 0.167757039 | -0.445976982 | 0.655613873 | 0.94727964 |
| 0.185640705 | 0.445970394 | 0.655618632 | 0.94727964 |
| 1.068106864 | 0.445965142 | 0.655622426 | 0.94727964 |
| 0.183158585 | 0.44595995 | 0.655626176 | 0.94727964 |
| 0.650210218 | -0.445857512 | 0.655700175 | 0.947325891 |
| 1.126915768 | -0.445827701 | 0.65572171 | 0.947325891 |
| 0.36269565 | 0.445809666 | 0.655734739 | 0.947325891 |
| 2.124161411 | 0.445786621 | 0.655751387 | 0.947325891 |
| 0.074574851 | 0.445689278 | 0.65582171 | 0.947393821 |
| 3.228561804 | 0.445617252 | 0.655873746 | 0.947432106 |
| 1.730986124 | -0.445586101 | 0.655896252 | 0.947432106 |
| 3.232814706 | -0.445555834 | 0.65591812 | 0.947432106 |
| 1.600505583 | 0.445356563 | 0.656062098 | 0.94756871 |
| 3.234577628 | -0.4453507 | 0.656066334 | 0.94756871 |
| 0.172072043 | 0.445328174 | 0.65608261 | 0.94756871 |
| 1.078935103 | -0.445235181 | 0.656149805 | 0.947614026 |
| 3.22903456 | 0.445220242 | 0.6561606 | 0.947614026 |
| 0.478280975 | 0.445096031 | 0.656250357 | 0.94764731 |
| 0.654591098 | -0.445066608 | 0.656271619 | 0.94764731 |
| 0.799200859 | 0.44504453 | 0.656287574 | 0.94764731 |
| 1.62104741 | 0.444986972 | 0.656329169 | 0.94764731 |
| 0.358120938 | 0.444984124 | 0.656331227 | 0.94764731 |
| 1.598283183 | -0.444955747 | 0.656351735 | 0.94764731 |
| 0.287461959 | -0.444913808 | 0.656382043 | 0.94764731 |
| 3.23370159 | -0.444903709 | 0.656389342 | 0.94764731 |
| 1.129617638 | -0.444897902 | 0.656393539 | 0.94764731 |
| 0.57497423 | 0.44486582 | 0.656416725 | 0.94764731 |
| 0.342797513 | -0.44477721 | 0.656480766 | 0.947677647 |
| 0.859524521 | 0.444772243 | 0.656484355 | 0.947677647 |
| 0.432515098 | -0.444682893 | 0.656548934 | 0.947737221 |
| 0.10034047 | -0.444642349 | 0.656578238 | 0.947743943 |

| | | | |
|---|---|---|---|
| 0.88703012 | 0.444557024 | 0.656639911 | 0.947743943 |
| 1.106522583 | -0.444555126 | 0.656641282 | 0.947743943 |
| 1.543499029 | -0.444538587 | 0.656653238 | 0.947743943 |
| 0.155124223 | -0.4445152 | 0.656670142 | 0.947743943 |
| 3.232685494 | 0.444445683 | 0.656720391 | 0.947782822 |
| 0.231500513 | -0.444366933 | 0.656777316 | 0.94779027 |
| 0.462949405 | -0.444313703 | 0.656815795 | 0.94779027 |
| 0.187482042 | 0.444273974 | 0.656844516 | 0.94779027 |
| 0.193457709 | 0.444216737 | 0.656885893 | 0.94779027 |
| 1.118910729 | -0.444109918 | 0.656963116 | 0.94779027 |
| 0.150486568 | 0.444060067 | 0.656999156 | 0.94779027 |
| 0.249450135 | -0.443961359 | 0.657070521 | 0.94779027 |
| 0.221224093 | 0.443960218 | 0.657071346 | 0.94779027 |
| 3.239024097 | -0.443948291 | 0.65707997 | 0.94779027 |
| 2.659413943 | -0.443923576 | 0.657097839 | 0.94779027 |
| 0.192592526 | 0.443874066 | 0.657133635 | 0.94779027 |
| 0.429380761 | -0.443861627 | 0.65714263 | 0.94779027 |
| 2.648336057 | -0.443789371 | 0.657194874 | 0.94779027 |
| 2.045053509 | 0.443726918 | 0.657240032 | 0.94779027 |
| 2.160861648 | 0.443726376 | 0.657240424 | 0.94779027 |
| 0.189166749 | -0.443704753 | 0.657256059 | 0.94779027 |
| 0.812874578 | -0.443671238 | 0.657280293 | 0.94779027 |
| 0.170328848 | -0.443663318 | 0.65728602 | 0.94779027 |
| 1.596529977 | -0.443663205 | 0.657286102 | 0.94779027 |
| 1.20314331 | -0.4436432 | 0.657300568 | 0.94779027 |
| 1.073313002 | -0.443630637 | 0.657309652 | 0.94779027 |
| 0.359081218 | 0.443593384 | 0.65733659 | 0.94779027 |
| 0.14113949 | 0.44354247 | 0.657373407 | 0.94779027 |
| 1.132062031 | 0.443505168 | 0.657400382 | 0.94779027 |
| 1.210484516 | 0.443484062 | 0.657415645 | 0.94779027 |
| 0.16763805 | -0.443361132 | 0.657504545 | 0.94779027 |
| 0.116937798 | -0.44330529 | 0.65754493 | 0.94779027 |
| 0.112026407 | -0.443303215 | 0.657546431 | 0.94779027 |
| 2.131740954 | -0.443289906 | 0.657556056 | 0.94779027 |
| 1.097525433 | 0.443247729 | 0.657586559 | 0.94779027 |
| 1.085735559 | 0.443240126 | 0.657592058 | 0.94779027 |
| 1.194668727 | 0.443220967 | 0.657605915 | 0.94779027 |
| 1.67060168 | -0.443215041 | 0.6576102 | 0.94779027 |
| 2.05957112 | 0.443212971 | 0.657611698 | 0.94779027 |
| 3.231951263 | -0.443195381 | 0.657624419 | 0.94779027 |
| 0.768714687 | 0.443191543 | 0.657627195 | 0.94779027 |
| 2.094717889 | 0.443190909 | 0.657627654 | 0.94779027 |
| 0.184002874 | 0.443189701 | 0.657628527 | 0.94779027 |
| 0.241356371 | 0.443181178 | 0.657634692 | 0.94779027 |
| 0.55984112 | -0.443054535 | 0.657726289 | 0.947880423 |

| | | | |
|---|---|---|---|
| 0.210712935 | -0.443030225 | 0.657743873 | 0.947880423 |
| 0.493197973 | 0.442969314 | 0.65778793 | 0.947910317 |
| 2.786405016 | -0.442854964 | 0.657870645 | 0.947932667 |
| 3.234033173 | -0.442843282 | 0.657879095 | 0.947932667 |
| 0.346720978 | -0.442767602 | 0.657933839 | 0.947932667 |
| 1.518520273 | 0.442732103 | 0.657959519 | 0.947932667 |
| 1.645435221 | -0.442731823 | 0.657959721 | 0.947932667 |
| 0.160154149 | -0.442728601 | 0.657962052 | 0.947932667 |
| 0.159127501 | -0.442722254 | 0.657966643 | 0.947932667 |
| 0.551358449 | -0.442642273 | 0.658024503 | 0.947957307 |
| 0.222049652 | -0.442634153 | 0.658030377 | 0.947957307 |
| 0.547025666 | -0.442550875 | 0.658090624 | 0.947973755 |
| 1.162953012 | -0.442530683 | 0.658105232 | 0.947973755 |
| 0.244535664 | 0.442467026 | 0.658151286 | 0.947973755 |
| 0.658273999 | -0.442464424 | 0.658153169 | 0.947973755 |
| 0.269399459 | -0.44245723 | 0.658158374 | 0.947973755 |
| 1.069383576 | 0.442412764 | 0.658190544 | 0.947976613 |
| 0.404170933 | -0.442390034 | 0.658206989 | 0.947976613 |
| 0.275022723 | -0.442302722 | 0.658270162 | 0.947996208 |
| 0.686024658 | -0.442297592 | 0.658273873 | 0.947996208 |
| 1.596165561 | -0.442274552 | 0.658290544 | 0.947996208 |
| 0.462889674 | -0.442232706 | 0.658320821 | 0.948000589 |
| 0.223808234 | 0.442205897 | 0.658340219 | 0.948000589 |
| 0.302415711 | -0.442169407 | 0.658366623 | 0.948005034 |
| 0.694615832 | -0.442108044 | 0.658411024 | 0.948035393 |
| 0.363476497 | -0.442002072 | 0.658487706 | 0.948112231 |
| 1.079903727 | 0.441956862 | 0.658520422 | 0.94812576 |
| 3.236336008 | 0.441818306 | 0.65862069 | 0.948236545 |
| 0.199928725 | -0.441754192 | 0.65866709 | 0.948269769 |
| 1.132631334 | -0.441698298 | 0.658707541 | 0.948275759 |
| 1.117406814 | -0.441683989 | 0.658717897 | 0.948275759 |
| 0.330339352 | -0.441527793 | 0.658830945 | 0.948355099 |
| 0.729627051 | 0.441480582 | 0.658865116 | 0.948355099 |
| 0.140568349 | -0.441457745 | 0.658881645 | 0.948355099 |
| 1.141732353 | -0.441430613 | 0.658901284 | 0.948355099 |
| 0.262560698 | 0.441426969 | 0.658903922 | 0.948355099 |
| 0.38672617 | 0.441302054 | 0.65899434 | 0.948355099 |
| 1.099925558 | 0.44129594 | 0.658998765 | 0.948355099 |
| 0.828389368 | 0.441291841 | 0.659001732 | 0.948355099 |
| 0.476198706 | 0.441289652 | 0.659003317 | 0.948355099 |
| 0.206705859 | -0.441235763 | 0.659042325 | 0.948355099 |
| 0.389272552 | 0.44121669 | 0.659056131 | 0.948355099 |
| 0.406493544 | -0.441179789 | 0.659082844 | 0.948355099 |
| 0.196743071 | -0.441168281 | 0.659091174 | 0.948355099 |
| 0.954779587 | 0.441149099 | 0.65910506 | 0.948355099 |

| | | | |
|---|---|---|---|
| 0.351516953 | 0.441124471 | 0.659122888 | 0.948355099 |
| 0.136418541 | 0.441074721 | 0.659158903 | 0.948373357 |
| 0.136418541 | 0.441074721 | 0.659158903 | 0.948373357 |
| 1.192606922 | -0.44092041 | 0.659270618 | 0.948437877 |
| 0.122214916 | -0.440893479 | 0.659290115 | 0.948437877 |
| 2.090768705 | -0.440865711 | 0.659310218 | 0.948437877 |
| 0.3279646 | -0.44085812 | 0.659315714 | 0.948437877 |
| 1.6186452 | 0.440851671 | 0.659320383 | 0.948437877 |
| 0.66571801 | 0.440813311 | 0.659348156 | 0.948444272 |
| 0.219213483 | -0.440708292 | 0.659424192 | 0.948488358 |
| 0.750645428 | 0.44070654 | 0.659425461 | 0.948488358 |
| 0.420004957 | 0.440476551 | 0.659591992 | 0.948608473 |
| 0.156261928 | -0.440463673 | 0.659601317 | 0.948608473 |
| 0.25785246 | -0.440441232 | 0.659617567 | 0.948608473 |
| 3.237193897 | -0.440432305 | 0.659624031 | 0.948608473 |
| 0.416060212 | -0.440430102 | 0.659625627 | 0.948608473 |
| 0.071741468 | 0.440312062 | 0.659711106 | 0.948697844 |
| 1.503117286 | -0.440152335 | 0.659826779 | 0.948797878 |
| 0.139553464 | 0.440103995 | 0.659861788 | 0.948797878 |
| 1.658817453 | -0.440095006 | 0.659868299 | 0.948797878 |
| 1.640340123 | -0.440044345 | 0.65990499 | 0.948797878 |
| 1.176501617 | -0.43989572 | 0.660012636 | 0.948797878 |
| 1.224869923 | -0.439888065 | 0.66001818 | 0.948797878 |
| 1.15572292 | -0.439829239 | 0.660060789 | 0.948797878 |
| 0.531161867 | -0.439807218 | 0.66007674 | 0.948797878 |
| 0.19100513 | 0.439788637 | 0.660090198 | 0.948797878 |
| 2.068685 | -0.439734387 | 0.660129494 | 0.948797878 |
| 0.183874364 | -0.439727645 | 0.660134378 | 0.948797878 |
| 2.088693337 | -0.439717796 | 0.660141512 | 0.948797878 |
| 0.253221406 | -0.439709961 | 0.660147187 | 0.948797878 |
| 0.605893158 | -0.439668722 | 0.660177059 | 0.948797878 |
| 1.663476038 | -0.43964966 | 0.660190867 | 0.948797878 |
| 2.813978698 | 0.439641002 | 0.660197139 | 0.948797878 |
| 0.475843175 | 0.439626715 | 0.660207488 | 0.948797878 |
| 0.25384793 | 0.439620234 | 0.660212183 | 0.948797878 |
| 2.015707361 | -0.439603847 | 0.660224054 | 0.948797878 |
| 0.539881982 | -0.439532986 | 0.660275386 | 0.94883811 |
| 2.679073574 | -0.439455411 | 0.660331584 | 0.948877138 |
| 0.122558802 | -0.439390624 | 0.660378519 | 0.948877138 |
| 1.195589126 | -0.439371278 | 0.660392534 | 0.948877138 |
| 0.491616056 | -0.439301875 | 0.660442816 | 0.948877138 |
| 0.448372655 | -0.439256203 | 0.660475905 | 0.948877138 |
| 0.143430018 | 0.439248346 | 0.660481597 | 0.948877138 |
| 0.659378774 | 0.439233914 | 0.660492054 | 0.948877138 |
| 1.186851913 | 0.439226487 | 0.660497435 | 0.948877138 |

| | | | |
|---|---|---|---|
| 0.362584585 | -0.439187599 | 0.66052561 | 0.948877138 |
| 1.027747615 | -0.439131296 | 0.660566404 | 0.948877138 |
| 2.66679237 | 0.439128151 | 0.660568682 | 0.948877138 |
| 0.436982483 | 0.439079957 | 0.660603602 | 0.948877138 |
| 1.418366274 | -0.439056148 | 0.660620853 | 0.948877138 |
| 2.0835736 | 0.439035822 | 0.66063558 | 0.948877138 |
| 0.433810575 | -0.438989537 | 0.660669117 | 0.948877138 |
| 0.140880972 | 0.43897846 | 0.660677144 | 0.948877138 |
| 3.237506511 | 0.438947895 | 0.660699291 | 0.948877138 |
| 1.243151106 | -0.43887203 | 0.660754265 | 0.94890342 |
| 0.594852884 | 0.438829776 | 0.660784884 | 0.94890342 |
| 2.643164467 | -0.438801371 | 0.660805467 | 0.94890342 |
| 0.208824344 | -0.438747814 | 0.660844277 | 0.94890342 |
| 0.124908088 | 0.438699772 | 0.660879092 | 0.94890342 |
| 0.496643529 | -0.43868902 | 0.660886884 | 0.94890342 |
| 1.595113076 | -0.438673017 | 0.660898481 | 0.94890342 |
| 0.236598544 | -0.438664988 | 0.6609043 | 0.94890342 |
| 0.672948671 | -0.438631791 | 0.660928358 | 0.948904452 |
| 1.234981426 | 0.438537697 | 0.66099655 | 0.948920756 |
| 0.562511798 | 0.438535857 | 0.660997883 | 0.948920756 |
| 2.04470771 | 0.438495393 | 0.661027209 | 0.948920756 |
| 0.096280352 | -0.438487306 | 0.66103307 | 0.948920756 |
| 0.132174267 | -0.438433749 | 0.661071886 | 0.948942972 |
| 0.116658331 | -0.438364981 | 0.661121727 | 0.948981013 |
| 2.085690835 | -0.438293569 | 0.661173487 | 0.948982886 |
| 2.085496281 | -0.438184893 | 0.661252259 | 0.948982886 |
| 0.17937714 | -0.438182914 | 0.661253693 | 0.948982886 |
| 0.167274923 | -0.438175106 | 0.661259353 | 0.948982886 |
| 0.315196017 | -0.438171061 | 0.661262285 | 0.948982886 |
| 0.333032435 | -0.438153351 | 0.661275122 | 0.948982886 |
| 0.398726769 | 0.438137769 | 0.661286417 | 0.948982886 |
| 2.675647628 | 0.438093868 | 0.661318239 | 0.948988042 |
| 0.740810772 | -0.438068413 | 0.661336691 | 0.948988042 |
| 0.470910133 | -0.438024015 | 0.661368875 | 0.949000731 |
| 0.094971911 | 0.437914035 | 0.661448601 | 0.949081636 |
| 2.652032907 | -0.437799736 | 0.661531462 | 0.949146061 |
| 1.089352629 | 0.437728774 | 0.661582908 | 0.949146061 |
| 1.519549415 | -0.437714542 | 0.661593227 | 0.949146061 |
| 0.615038751 | 0.437700139 | 0.661603669 | 0.949146061 |
| 2.061679893 | 0.437691096 | 0.661610225 | 0.949146061 |
| 3.23164093 | -0.437567407 | 0.661699903 | 0.949224413 |
| 0.621763339 | 0.437550785 | 0.661711954 | 0.949224413 |
| 0.852722618 | 0.437519165 | 0.66173488 | 0.949224413 |
| 0.357325788 | -0.437485408 | 0.661759356 | 0.949226033 |
| 0.494040227 | 0.43738034 | 0.66183554 | 0.94930182 |

| | | | |
| --- | --- | --- | --- |
| 1.583661399 | 0.437263145 | 0.66192052 | 0.949385452 |
| 0.21963984 | -0.437214237 | 0.661955986 | 0.949385452 |
| 0.235836051 | 0.437203325 | 0.661963898 | 0.949385452 |
| 0.506660043 | -0.437123636 | 0.662021687 | 0.949397197 |
| 0.078860254 | 0.437119736 | 0.662024515 | 0.949397197 |
| 3.228362793 | -0.437092638 | 0.662044166 | 0.949397197 |
| 0.336521653 | 0.437053179 | 0.662072782 | 0.949397197 |
| 0.225494177 | -0.436903629 | 0.66218124 | 0.949397197 |
| 3.228974306 | -0.436903566 | 0.662181286 | 0.949397197 |
| 1.126228824 | 0.436902244 | 0.662182245 | 0.949397197 |
| 1.126228824 | 0.436902244 | 0.662182245 | 0.949397197 |
| 1.126228824 | 0.436902244 | 0.662182245 | 0.949397197 |
| 1.083061124 | -0.436819324 | 0.662242384 | 0.94944994 |
| 0.166829784 | 0.436699401 | 0.662329364 | 0.949515709 |
| 1.565505115 | 0.436670511 | 0.662350318 | 0.949515709 |
| 3.228002898 | -0.43665948 | 0.662358319 | 0.949515709 |
| 1.614580654 | -0.436593888 | 0.662405896 | 0.949550433 |
| 0.242548128 | -0.436478502 | 0.662489594 | 0.949636931 |
| 2.131000148 | -0.43639479 | 0.662550318 | 0.949652536 |
| 0.190056922 | -0.436367527 | 0.662570096 | 0.949652536 |
| 0.175225587 | -0.436366898 | 0.662570552 | 0.949652536 |
| 0.592834511 | 0.436178348 | 0.662707336 | 0.949791568 |
| 0.420104178 | -0.436152864 | 0.662725824 | 0.949791568 |
| 0.520856274 | -0.436089951 | 0.662771468 | 0.949791568 |
| 0.143443412 | 0.436078027 | 0.662780119 | 0.949791568 |
| 0.492248886 | 0.436072186 | 0.662784356 | 0.949791568 |
| 0.380300012 | -0.435909323 | 0.66290252 | 0.949927419 |
| 2.750010459 | -0.435853894 | 0.662942739 | 0.949951571 |
| 2.616461617 | 0.435785876 | 0.662992093 | 0.949988811 |
| 0.354488405 | -0.435748699 | 0.663019068 | 0.949992287 |
| 0.524017413 | 0.435706042 | 0.663050022 | 0.949992287 |
| 0.477965238 | 0.43568593 | 0.663064615 | 0.949992287 |
| 2.673601974 | -0.43562183 | 0.66311113 | 0.949996886 |
| 0.768817353 | 0.435611547 | 0.663118592 | 0.949996886 |
| 2.099646816 | 0.435584909 | 0.663137922 | 0.949996886 |
| 3.232396794 | 0.435545841 | 0.663166273 | 0.950004028 |
| 3.236176835 | -0.435462555 | 0.663226713 | 0.95003558 |
| 0.140608541 | -0.435451092 | 0.663235032 | 0.95003558 |
| 1.118006301 | 0.435282769 | 0.66335719 | 0.950177088 |
| 0.179312954 | 0.435247729 | 0.663382621 | 0.95018004 |
| 0.538322137 | -0.435179927 | 0.663431832 | 0.950198905 |
| 0.206101687 | -0.435128476 | 0.663469175 | 0.950198905 |
| 0.517524875 | 0.435102196 | 0.66348825 | 0.950198905 |
| 0.409621951 | 0.435100784 | 0.663489275 | 0.950198905 |
| 1.310847211 | 0.43495924 | 0.663592014 | 0.950223729 |

| | | | |
|---|---|---|---|
| 0.168611344 | 0.434938977 | 0.663606722 | 0.950223729 |
| 0.215182731 | 0.434925282 | 0.663616663 | 0.950223729 |
| 0.367535205 | -0.434917079 | 0.663622617 | 0.950223729 |
| 0.264915092 | -0.434858069 | 0.663665452 | 0.950223729 |
| 0.085280145 | -0.434855621 | 0.663667229 | 0.950223729 |
| 3.238933123 | -0.43481621 | 0.663695838 | 0.950223729 |
| 0.401741221 | -0.434773733 | 0.663726673 | 0.950223729 |
| 0.534530101 | -0.434644553 | 0.663820451 | 0.950223729 |
| 3.238276057 | 0.434644228 | 0.663820686 | 0.950223729 |
| 0.516294263 | 0.43462297 | 0.663836119 | 0.950223729 |
| 1.156846094 | 0.434621484 | 0.663837198 | 0.950223729 |
| 1.336344168 | -0.434535465 | 0.663899647 | 0.950223729 |
| 2.066535956 | -0.434488116 | 0.663934022 | 0.950223729 |
| 1.273452057 | 0.434483961 | 0.663937039 | 0.950223729 |
| 1.131599754 | -0.43446569 | 0.663950305 | 0.950223729 |
| 1.191711935 | 0.43434207 | 0.664040058 | 0.950223729 |
| 1.655808329 | 0.434309146 | 0.664063963 | 0.950223729 |
| 0.362584744 | -0.434243138 | 0.664111891 | 0.950223729 |
| 0.282437696 | -0.434237981 | 0.664115635 | 0.950223729 |
| 0.216790832 | -0.434221057 | 0.664127923 | 0.950223729 |
| 2.665167068 | 0.434183904 | 0.6641549 | 0.950223729 |
| 2.096807922 | -0.434163606 | 0.66416964 | 0.950223729 |
| 0.34429048 | -0.434161018 | 0.664171518 | 0.950223729 |
| 0.174479274 | 0.434146609 | 0.664181981 | 0.950223729 |
| 0.301766662 | 0.434142043 | 0.664185296 | 0.950223729 |
| 0.167824755 | -0.434121554 | 0.664200174 | 0.950223729 |
| 0.432790061 | 0.434104342 | 0.664212673 | 0.950223729 |
| 1.364446055 | 0.434101544 | 0.664214704 | 0.950223729 |
| 1.239503589 | 0.434073164 | 0.664235312 | 0.950223729 |
| 1.380511951 | -0.434053235 | 0.664249784 | 0.950223729 |
| 1.582955983 | 0.434046762 | 0.664254484 | 0.950223729 |
| 0.217076419 | 0.434010866 | 0.664280551 | 0.950227584 |
| 1.338502285 | -0.433934852 | 0.664335751 | 0.950273112 |
| 1.105258171 | 0.43384604 | 0.664400246 | 0.950331933 |
| 0.569904345 | 0.43381096 | 0.664425722 | 0.950332038 |
| 0.529088386 | -0.433779321 | 0.6644487 | 0.950332038 |
| 0.665997316 | 0.433744942 | 0.664473667 | 0.950332038 |
| 0.367739463 | 0.43370108 | 0.664505522 | 0.950332038 |
| 0.684927879 | -0.433646189 | 0.664545388 | 0.950332038 |
| 0.323359565 | -0.433629598 | 0.664557438 | 0.950332038 |
| 2.104526482 | 0.433527905 | 0.664631298 | 0.950332038 |
| 0.190282556 | 0.433469137 | 0.664673983 | 0.950332038 |
| 0.663130782 | -0.433396812 | 0.664726516 | 0.950332038 |
| 1.708662005 | -0.433395667 | 0.664727348 | 0.950332038 |
| 1.569090658 | -0.433392888 | 0.664729367 | 0.950332038 |

| | | | |
|---|---|---|---|
| 3.242640554 | 0.433358426 | 0.664754398 | 0.950332038 |
| 2.691039038 | -0.433342365 | 0.664766065 | 0.950332038 |
| 0.657206243 | -0.433338542 | 0.664768842 | 0.950332038 |
| 0.105612097 | 0.433333777 | 0.664772303 | 0.950332038 |
| 0.085422105 | 0.433310787 | 0.664789002 | 0.950332038 |
| 0.410978869 | -0.43329885 | 0.664797674 | 0.950332038 |
| 1.055534793 | 0.433241327 | 0.664839458 | 0.9503486 |
| 0.653625724 | 0.433218544 | 0.664856008 | 0.9503486 |
| 1.413864197 | -0.433116684 | 0.664930002 | 0.9503682 |
| 0.128282037 | -0.43310804 | 0.664936282 | 0.9503682 |
| 0.426048874 | 0.433091292 | 0.664948449 | 0.9503682 |
| 3.238287463 | 0.433050996 | 0.664977722 | 0.9503682 |
| 0.669428966 | 0.433038785 | 0.664986594 | 0.9503682 |
| 0.554594888 | 0.432953533 | 0.665048527 | 0.950412557 |
| 2.65550654 | -0.432837802 | 0.665132609 | 0.950412557 |
| 0.08297034 | 0.432809485 | 0.665153182 | 0.950412557 |
| 0.702024978 | -0.432806257 | 0.665155527 | 0.950412557 |
| 0.35171754 | -0.432771052 | 0.665181105 | 0.950412557 |
| 0.138590106 | 0.432767893 | 0.665183401 | 0.950412557 |
| 0.400957429 | -0.432759574 | 0.665189445 | 0.950412557 |
| 0.532522098 | -0.432673844 | 0.665251734 | 0.950412557 |
| 3.234231905 | 0.432621387 | 0.66528985 | 0.950412557 |
| 1.69055326 | -0.432554985 | 0.665338098 | 0.950412557 |
| 0.512390756 | -0.432550383 | 0.665341442 | 0.950412557 |
| 0.166418509 | -0.432539403 | 0.665349421 | 0.950412557 |
| 1.545002767 | 0.432519713 | 0.665363728 | 0.950412557 |
| 1.695857745 | -0.432507488 | 0.665372611 | 0.950412557 |
| 0.564776367 | 0.432494115 | 0.665382328 | 0.950412557 |
| 0.203666271 | -0.432481296 | 0.665391644 | 0.950412557 |
| 2.129255297 | -0.432359517 | 0.665480136 | 0.950457232 |
| 0.461229766 | 0.432351275 | 0.665486126 | 0.950457232 |
| 0.203522272 | 0.432341745 | 0.665493051 | 0.950457232 |
| 0.169981134 | 0.432224797 | 0.665578038 | 0.950484428 |
| 1.247193167 | -0.432192479 | 0.665601525 | 0.950484428 |
| 0.168807328 | -0.432157371 | 0.66562704 | 0.950484428 |
| 0.73379337 | -0.432130156 | 0.665646818 | 0.950484428 |
| 0.289320612 | -0.43203933 | 0.665712829 | 0.950484428 |
| 3.232004049 | 0.432003242 | 0.665739057 | 0.950484428 |
| 0.383668445 | -0.431995076 | 0.665744992 | 0.950484428 |
| 1.663594493 | -0.431981199 | 0.665755078 | 0.950484428 |
| 0.566686421 | -0.43196773 | 0.665764867 | 0.950484428 |
| 0.376577843 | 0.431958777 | 0.665771374 | 0.950484428 |
| 0.372620132 | -0.431923687 | 0.665796878 | 0.950484428 |
| 2.7942383 | 0.431883506 | 0.665826083 | 0.950484428 |
| 0.272375259 | -0.431761561 | 0.665914719 | 0.950484428 |

| | | | |
|---|---|---|---|
| 0.267024102 | 0.43170203 | 0.665957992 | 0.950484428 |
| 2.660480259 | -0.431642946 | 0.66600094 | 0.950484428 |
| 0.626199292 | -0.431623931 | 0.666014763 | 0.950484428 |
| 0.10709425 | -0.431598496 | 0.666033252 | 0.950484428 |
| 1.644878994 | 0.431564161 | 0.666058211 | 0.950484428 |
| 0.135376175 | 0.431544484 | 0.666072515 | 0.950484428 |
| 0.235951429 | 0.431517508 | 0.666092125 | 0.950484428 |
| 2.087239394 | 0.431514799 | 0.666094094 | 0.950484428 |
| 0.081294941 | 0.431438847 | 0.666149309 | 0.950484428 |
| 3.234072597 | -0.431423765 | 0.666160273 | 0.950484428 |
| 2.683887677 | 0.431423721 | 0.666160305 | 0.950484428 |
| 0.104779333 | -0.431389923 | 0.666184876 | 0.950484428 |
| 1.116908125 | -0.431381125 | 0.666191272 | 0.950484428 |
| 0.678869021 | 0.431329823 | 0.666228568 | 0.950484428 |
| 3.234779638 | 0.431329818 | 0.666228572 | 0.950484428 |
| 0.555777795 | -0.431311072 | 0.666242201 | 0.950484428 |
| 0.313714565 | -0.431276985 | 0.666266983 | 0.950484428 |
| 2.633482054 | -0.431267282 | 0.666274037 | 0.950484428 |
| 1.594940145 | 0.431249525 | 0.666286947 | 0.950484428 |
| 2.141226035 | -0.431231003 | 0.666300413 | 0.950484428 |
| 0.463655562 | 0.43122204 | 0.66630693 | 0.950484428 |
| 1.256558133 | 0.431141436 | 0.666365533 | 0.950515666 |
| 0.091736087 | -0.431106614 | 0.666390852 | 0.950515666 |
| 0.579504653 | 0.431081023 | 0.666409459 | 0.950515666 |
| 0.331216388 | 0.431048882 | 0.666432828 | 0.950515666 |
| 0.411400562 | -0.430988584 | 0.666476671 | 0.950515666 |
| 0.352501726 | -0.430968477 | 0.666491292 | 0.950515666 |
| 0.441220537 | -0.430966847 | 0.666492477 | 0.950515666 |
| 1.757799061 | -0.430893439 | 0.666545854 | 0.950519008 |
| 1.601377594 | -0.430789952 | 0.666621106 | 0.950519008 |
| 0.082325103 | -0.430773977 | 0.666632723 | 0.950519008 |
| 0.68516513 | 0.430746042 | 0.666653037 | 0.950519008 |
| 1.651912495 | 0.43071709 | 0.666674091 | 0.950519008 |
| 0.467125475 | -0.430699426 | 0.666686936 | 0.950519008 |
| 2.607848087 | 0.430691847 | 0.666692448 | 0.950519008 |
| 0.14204441 | 0.430680451 | 0.666700735 | 0.950519008 |
| 3.227656128 | 0.430642128 | 0.666728604 | 0.950519008 |
| 3.227656128 | 0.430642128 | 0.666728604 | 0.950519008 |
| 1.110368085 | 0.430539169 | 0.666803481 | 0.950592423 |
| 0.233330425 | 0.430327954 | 0.666957096 | 0.950766532 |
| 0.295061777 | -0.430252645 | 0.66701187 | 0.950766532 |
| 0.4650873 | 0.430232208 | 0.667026735 | 0.950766532 |
| 1.104884846 | -0.430142 | 0.66709235 | 0.950766532 |
| 2.029225487 | 0.430128879 | 0.667101894 | 0.950766532 |
| 0.60408325 | -0.430103794 | 0.667120141 | 0.950766532 |

| | | | |
|---|---|---|---|
| 0.64272565 | -0.430080139 | 0.667137347 | 0.950766532 |
| 0.459613914 | -0.430019598 | 0.667181385 | 0.950766532 |
| 1.570578979 | 0.430016075 | 0.667183948 | 0.950766532 |
| 0.54934914 | 0.430007309 | 0.667190324 | 0.950766532 |
| 0.148306749 | 0.430001098 | 0.667194842 | 0.950766532 |
| 0.252723037 | 0.42993903 | 0.667239993 | 0.950766532 |
| 0.445016445 | -0.429924313 | 0.667250699 | 0.950766532 |
| 0.325329505 | 0.429907849 | 0.667262676 | 0.950766532 |
| 2.067586881 | 0.429889013 | 0.667276378 | 0.950766532 |
| 2.678507824 | 0.429844059 | 0.667309081 | 0.950769028 |
| 0.347259069 | 0.429822315 | 0.667324899 | 0.950769028 |
| 0.103122582 | -0.42975775 | 0.66737187 | 0.950773929 |
| 3.233476469 | 0.429674298 | 0.667432582 | 0.950773929 |
| 0.1880183 | -0.429634229 | 0.667461734 | 0.950773929 |
| 0.21252406 | 0.429627189 | 0.667466856 | 0.950773929 |
| 0.142075718 | 0.429603192 | 0.667484315 | 0.950773929 |
| 0.164888976 | 0.429593187 | 0.667491594 | 0.950773929 |
| 0.138618988 | 0.429592585 | 0.667492032 | 0.950773929 |
| 0.769235468 | 0.429551977 | 0.667521577 | 0.950782704 |
| 0.306104874 | 0.429463806 | 0.667585728 | 0.950827015 |
| 0.362943814 | 0.429406957 | 0.667627092 | 0.950827015 |
| 1.170785746 | -0.429384299 | 0.667643578 | 0.950827015 |
| 0.812117021 | -0.429380653 | 0.667646231 | 0.950827015 |
| 3.235982773 | -0.429288053 | 0.66771361 | 0.950858615 |
| 1.142721117 | 0.429206259 | 0.667773128 | 0.950858615 |
| 0.671779546 | 0.429198947 | 0.667778449 | 0.950858615 |
| 1.237174422 | -0.429190038 | 0.667784932 | 0.950858615 |
| 2.034867932 | -0.429182561 | 0.667790373 | 0.950858615 |
| 0.166449779 | -0.42911413 | 0.667840169 | 0.950858615 |
| 0.70372646 | -0.429082589 | 0.667863123 | 0.950858615 |
| 3.235017411 | 0.42906977 | 0.667872451 | 0.950858615 |
| 0.124508337 | 0.429015901 | 0.667911653 | 0.950858615 |
| 0.142155983 | 0.429009923 | 0.667916004 | 0.950858615 |
| 0.22783116 | 0.428938047 | 0.667968311 | 0.950858615 |
| 0.316919235 | -0.428912557 | 0.667986862 | 0.950858615 |
| 0.307363577 | -0.428895641 | 0.667999173 | 0.950858615 |
| 0.094702357 | -0.428868705 | 0.668018776 | 0.950858615 |
| 0.311075631 | -0.428855506 | 0.668028382 | 0.950858615 |
| 2.800927552 | 0.428832983 | 0.668044774 | 0.950858615 |
| 1.058256375 | 0.428760615 | 0.668097444 | 0.950858615 |
| 1.163948763 | 0.428741129 | 0.668111626 | 0.950858615 |
| 0.162478619 | 0.428706158 | 0.668137079 | 0.950858615 |
| 0.187830279 | 0.428702218 | 0.668139946 | 0.950858615 |
| 0.584553802 | -0.428609295 | 0.66820758 | 0.950858615 |
| 0.441979359 | 0.42860515 | 0.668210597 | 0.950858615 |

| | | | |
|---|---|---|---|
| 2.344653967 | -0.428544618 | 0.668254657 | 0.950858615 |
| 3.23175545 | 0.428536846 | 0.668260313 | 0.950858615 |
| 0.087384542 | 0.428518531 | 0.668273645 | 0.950858615 |
| 0.286610961 | -0.428441904 | 0.668329422 | 0.950858615 |
| 0.955257842 | -0.428437966 | 0.668332289 | 0.950858615 |
| 0.543145366 | -0.428386402 | 0.668369823 | 0.950858615 |
| 0.316194842 | 0.428320048 | 0.668418125 | 0.950858615 |
| 0.184756616 | -0.428257613 | 0.668463575 | 0.950858615 |
| 3.227075443 | -0.428257085 | 0.668463959 | 0.950858615 |
| 0.284205664 | -0.428252081 | 0.668467602 | 0.950858615 |
| 0.699706214 | -0.428243273 | 0.668474014 | 0.950858615 |
| 0.786299563 | 0.42823058 | 0.668483255 | 0.950858615 |
| 3.233409214 | -0.428225496 | 0.668486956 | 0.950858615 |
| 2.739747851 | 0.427920943 | 0.668708679 | 0.951085346 |
| 0.459137375 | -0.427916326 | 0.668712041 | 0.951085346 |
| 1.265950316 | 0.427910156 | 0.668716533 | 0.951085346 |
| 0.929160232 | -0.427844126 | 0.668764608 | 0.951105966 |
| 0.288414663 | -0.427825986 | 0.668777816 | 0.951105966 |
| 0.097966676 | 0.427659984 | 0.668898687 | 0.951188136 |
| 2.704680712 | 0.427589947 | 0.668949686 | 0.951188136 |
| 0.416200944 | 0.427589799 | 0.668949794 | 0.951188136 |
| 1.12063699 | 0.427549035 | 0.668979478 | 0.951188136 |
| 0.125407488 | 0.427543732 | 0.66898334 | 0.951188136 |
| 1.875160189 | -0.427515827 | 0.66900366 | 0.951188136 |
| 1.572027575 | 0.427495063 | 0.66901878 | 0.951188136 |
| 0.319970308 | 0.427488578 | 0.669023503 | 0.951188136 |
| 3.235235624 | 0.427455395 | 0.669047667 | 0.951188136 |
| 0.280184668 | 0.427352719 | 0.66912244 | 0.951188136 |
| 0.087151243 | 0.427347161 | 0.669126487 | 0.951188136 |
| 2.024399702 | -0.427280711 | 0.66917488 | 0.951188136 |
| 0.500524489 | 0.427233744 | 0.669209086 | 0.951188136 |
| 2.716734426 | 0.427214432 | 0.66922315 | 0.951188136 |
| 2.716734426 | 0.427214432 | 0.66922315 | 0.951188136 |
| 0.495253985 | 0.427077066 | 0.669323197 | 0.951188136 |
| 0.088891205 | -0.427033752 | 0.669354744 | 0.951188136 |
| 1.646474897 | -0.427015013 | 0.669368393 | 0.951188136 |
| 1.206153604 | 0.426946599 | 0.669418223 | 0.951188136 |
| 0.367419982 | 0.426922571 | 0.669435725 | 0.951188136 |
| 1.74029895 | 0.42690201 | 0.669450702 | 0.951188136 |
| 0.685481856 | -0.426900774 | 0.669451602 | 0.951188136 |
| 0.477112743 | -0.426881663 | 0.669465522 | 0.951188136 |
| 2.710279855 | -0.426822238 | 0.669508808 | 0.951188136 |
| 1.14013811 | -0.426803809 | 0.669522232 | 0.951188136 |
| 0.687836126 | -0.426774117 | 0.66954386 | 0.951188136 |
| 1.106230988 | 0.426773221 | 0.669544513 | 0.951188136 |

| | | | |
|---|---|---|---|
| 0.450751124 | 0.426757972 | 0.669555621 | 0.951188136 |
| 0.493256961 | -0.426718192 | 0.669584599 | 0.951188136 |
| 0.092582345 | -0.426627094 | 0.66965096 | 0.951188136 |
| 1.60170915 | 0.42661973 | 0.669656325 | 0.951188136 |
| 1.60170915 | 0.42661973 | 0.669656325 | 0.951188136 |
| 1.629315923 | -0.42657562 | 0.669688459 | 0.951188136 |
| 2.068743362 | 0.426568892 | 0.66969336 | 0.951188136 |
| 2.070894476 | -0.426547799 | 0.669708726 | 0.951188136 |
| 2.020578446 | -0.42652668 | 0.669724111 | 0.951188136 |
| 0.523900042 | 0.426514595 | 0.669732915 | 0.951188136 |
| 0.470529369 | -0.426474912 | 0.669761825 | 0.951188136 |
| 3.235208436 | -0.426460003 | 0.669772687 | 0.951188136 |
| 0.207964729 | -0.426433892 | 0.669791709 | 0.951188136 |
| 2.56469541 | -0.426344616 | 0.669856752 | 0.951188136 |
| 1.16689158 | 0.42634434 | 0.669856953 | 0.951188136 |
| 3.234366916 | -0.426341218 | 0.669859228 | 0.951188136 |
| 0.552379873 | -0.426333338 | 0.669864969 | 0.951188136 |
| 3.239563199 | -0.426277847 | 0.669905398 | 0.95119899 |
| 0.974187416 | 0.426258625 | 0.669919403 | 0.95119899 |
| 0.342444061 | 0.426123947 | 0.670017532 | 0.951299396 |
| 0.225136828 | 0.426065007 | 0.670060477 | 0.951299396 |
| 0.852254173 | -0.426032294 | 0.670084315 | 0.951299396 |
| 1.533372278 | -0.425975538 | 0.670125671 | 0.951299396 |
| 1.599932875 | -0.425952741 | 0.670142283 | 0.951299396 |
| 1.083051704 | -0.425875348 | 0.670198679 | 0.951299396 |
| 0.336346542 | 0.425835743 | 0.67022754 | 0.951299396 |
| 0.350930697 | 0.425811275 | 0.670245371 | 0.951299396 |
| 0.206534721 | -0.425775122 | 0.670271716 | 0.951299396 |
| 0.154471948 | -0.425732075 | 0.670303087 | 0.951299396 |
| 0.472913871 | 0.425678616 | 0.670342046 | 0.951299396 |
| 0.233762677 | -0.425634401 | 0.670374269 | 0.951299396 |
| 2.661653023 | -0.425601058 | 0.670398569 | 0.951299396 |
| 0.528906405 | 0.425527413 | 0.670452242 | 0.951299396 |
| 0.479051001 | 0.425525535 | 0.670453611 | 0.951299396 |
| 0.218179069 | -0.425519217 | 0.670458216 | 0.951299396 |
| 0.46966727 | 0.425504918 | 0.670468638 | 0.951299396 |
| 2.087859756 | 0.425413405 | 0.670535336 | 0.951299396 |
| 0.197853177 | 0.425322888 | 0.670601311 | 0.951299396 |
| 0.502815389 | -0.425307392 | 0.670612606 | 0.951299396 |
| 1.593707008 | 0.425292322 | 0.67062359 | 0.951299396 |
| 0.485943413 | -0.425282207 | 0.670630963 | 0.951299396 |
| 1.238364561 | 0.425247646 | 0.670656155 | 0.951299396 |
| 1.6500645 | 0.425241156 | 0.670660885 | 0.951299396 |
| 1.513321336 | -0.425215377 | 0.670679676 | 0.951299396 |
| 1.117612631 | -0.425198398 | 0.670692052 | 0.951299396 |

| | | | |
|---|---|---|---|
| 2.675133513 | -0.425186497 | 0.670700727 | 0.951299396 |
| 0.204103406 | -0.425097597 | 0.67076553 | 0.951299396 |
| 0.232489277 | -0.425096601 | 0.670766255 | 0.951299396 |
| 1.133395459 | -0.425076885 | 0.670780627 | 0.951299396 |
| 0.693150307 | 0.4250529 | 0.670798112 | 0.951299396 |
| 0.392868103 | 0.425045131 | 0.670803775 | 0.951299396 |
| 0.341186778 | -0.425026944 | 0.670817033 | 0.951299396 |
| 0.207429099 | -0.424965125 | 0.670862098 | 0.951299396 |
| 2.041336822 | -0.424958089 | 0.670867228 | 0.951299396 |
| 0.249956718 | 0.424943491 | 0.670877869 | 0.951299396 |
| 1.036765564 | 0.424935703 | 0.670883547 | 0.951299396 |
| 0.116788211 | -0.424906545 | 0.670904803 | 0.951299396 |
| 2.048729808 | 0.424885216 | 0.670920352 | 0.951299396 |
| 2.678113945 | -0.42487377 | 0.670928697 | 0.951299396 |
| 0.676362603 | -0.424845346 | 0.670949419 | 0.951299396 |
| 0.606877728 | 0.4247548 | 0.671015431 | 0.951359814 |
| 0.786278495 | -0.424702187 | 0.671053789 | 0.951381022 |
| 0.496402094 | 0.424656411 | 0.671087164 | 0.951395164 |
| 0.265050834 | 0.424610595 | 0.671120568 | 0.951409346 |
| 0.226370099 | 0.424504824 | 0.671197688 | 0.951467433 |
| 0.25610209 | 0.424490207 | 0.671208346 | 0.951467433 |
| 0.542080846 | -0.424453918 | 0.671234806 | 0.951471768 |
| 2.652888887 | -0.424360405 | 0.671302992 | 0.951490486 |
| 2.701274868 | -0.424315923 | 0.671335428 | 0.951490486 |
| 0.505612045 | 0.424307961 | 0.671341234 | 0.951490486 |
| 2.673333397 | -0.424307432 | 0.67134162 | 0.951490486 |
| 1.166089663 | 0.424267957 | 0.671370405 | 0.951498115 |
| 0.893880352 | 0.424226603 | 0.671400561 | 0.951507687 |
| 0.532549543 | 0.424002574 | 0.671563936 | 0.951615369 |
| 1.704281939 | -0.42399456 | 0.671569781 | 0.951615369 |
| 1.168981226 | -0.423985162 | 0.671576634 | 0.951615369 |
| 0.414054475 | -0.423963542 | 0.671592402 | 0.951615369 |
| 2.661125975 | -0.423912036 | 0.671629966 | 0.951615369 |
| 0.52879972 | 0.423907857 | 0.671633014 | 0.951615369 |
| 1.389501054 | -0.423826256 | 0.671692528 | 0.951615369 |
| 0.095662489 | 0.423823802 | 0.671694318 | 0.951615369 |
| 0.389758467 | 0.423767418 | 0.671735442 | 0.951615369 |
| 1.706928902 | -0.423737302 | 0.671757408 | 0.951615369 |
| 1.706928902 | -0.423737302 | 0.671757408 | 0.951615369 |
| 1.706928902 | -0.423737302 | 0.671757408 | 0.951615369 |
| 0.573772548 | 0.423658685 | 0.67181475 | 0.951645207 |
| 0.630951243 | -0.423640917 | 0.67182771 | 0.951645207 |
| 0.325653156 | 0.423598385 | 0.671858733 | 0.951645207 |
| 3.236992677 | -0.423580066 | 0.671872096 | 0.951645207 |
| 0.473600518 | 0.423455651 | 0.671962849 | 0.951740595 |

| | | | |
|---|---|---|---|
| 1.528914835 | -0.423253154 | 0.672110569 | 0.951838758 |
| 1.613621792 | -0.423238831 | 0.672121018 | 0.951838758 |
| 0.372537369 | 0.423234224 | 0.672124379 | 0.951838758 |
| 1.159007668 | -0.42315772 | 0.672180192 | 0.951838758 |
| 3.240037133 | 0.423148332 | 0.672187041 | 0.951838758 |
| 0.422596252 | 0.423092546 | 0.67222774 | 0.951838758 |
| 0.397888339 | 0.423060746 | 0.672250942 | 0.951838758 |
| 2.695175052 | 0.423048829 | 0.672259636 | 0.951838758 |
| 0.203421237 | -0.423041316 | 0.672265117 | 0.951838758 |
| 0.21838942 | -0.423039744 | 0.672266264 | 0.951838758 |
| 0.633016735 | -0.422934859 | 0.672342788 | 0.951904798 |
| 3.233506515 | 0.422911637 | 0.672359732 | 0.951904798 |
| 0.375081246 | -0.422810217 | 0.672433732 | 0.951961 |
| 1.156781252 | 0.422716687 | 0.672501979 | 0.951961 |
| 0.227096941 | 0.422713956 | 0.672503972 | 0.951961 |
| 0.58238954 | 0.42259068 | 0.672593927 | 0.951961 |
| 2.092716602 | -0.422569494 | 0.672609388 | 0.951961 |
| 0.852702407 | -0.422433722 | 0.672708468 | 0.951961 |
| 0.205540372 | 0.422375642 | 0.672750854 | 0.951961 |
| 0.099888329 | 0.422334692 | 0.67278074 | 0.951961 |
| 0.408119652 | 0.422325408 | 0.672787515 | 0.951961 |
| 0.575303664 | 0.422272127 | 0.672826401 | 0.951961 |
| 0.294730743 | 0.42222985 | 0.672857256 | 0.951961 |
| 0.261030204 | -0.422223902 | 0.672861597 | 0.951961 |
| 0.163716073 | -0.422198266 | 0.672880307 | 0.951961 |
| 0.409795405 | -0.422173159 | 0.672898631 | 0.951961 |
| 0.212993985 | 0.42217069 | 0.672900434 | 0.951961 |
| 0.128607095 | 0.422090924 | 0.672958653 | 0.951961 |
| 0.540934018 | 0.422061247 | 0.672980313 | 0.951961 |
| 2.692804798 | 0.42189962 | 0.673098288 | 0.951961 |
| 1.970865414 | 0.421898782 | 0.673098899 | 0.951961 |
| 1.023888246 | -0.421871257 | 0.673118991 | 0.951961 |
| 1.261550777 | 0.421820653 | 0.67315593 | 0.951961 |
| 0.891737968 | 0.421690258 | 0.673251116 | 0.951961 |
| 2.678960329 | 0.421689634 | 0.673251572 | 0.951961 |
| 3.232554668 | 0.421678348 | 0.67325981 | 0.951961 |
| 2.155396013 | -0.421653291 | 0.673278102 | 0.951961 |
| 0.128797811 | 0.421566795 | 0.673341247 | 0.951961 |
| 0.173680741 | 0.421514492 | 0.673379431 | 0.951961 |
| 0.504270347 | 0.421493537 | 0.67339473 | 0.951961 |
| 0.298411286 | 0.421456819 | 0.673421536 | 0.951961 |
| 0.503970394 | 0.421435802 | 0.673436881 | 0.951961 |
| 0.678735255 | -0.421431016 | 0.673440374 | 0.951961 |
| 0.234916415 | -0.421383189 | 0.673475293 | 0.951961 |
| 0.110864752 | -0.421247571 | 0.673574311 | 0.951961 |

| | | | |
|---|---|---|---|
| 0.618936376 | -0.421131343 | 0.673659176 | 0.951961 |
| 0.541143507 | -0.421129228 | 0.67366072 | 0.951961 |
| 1.131553662 | -0.421124461 | 0.6736642 | 0.951961 |
| 2.048251156 | 0.421103314 | 0.673679642 | 0.951961 |
| 0.13381657 | -0.42109087 | 0.673688728 | 0.951961 |
| 0.309834795 | 0.421088201 | 0.673690677 | 0.951961 |
| 0.442329974 | -0.421049101 | 0.673719227 | 0.951961 |
| 3.227091247 | 0.421040686 | 0.673725372 | 0.951961 |
| 0.219037394 | 0.421008189 | 0.673749102 | 0.951961 |
| 0.345432331 | 0.420955203 | 0.673787793 | 0.951961 |
| 1.186126779 | 0.420935332 | 0.673802304 | 0.951961 |
| 3.236541856 | -0.420933002 | 0.673804006 | 0.951961 |
| 0.249156463 | 0.420832862 | 0.673877134 | 0.951961 |
| 0.605574593 | -0.420807111 | 0.673895938 | 0.951961 |
| 1.268089767 | -0.42077015 | 0.67392293 | 0.951961 |
| 0.306551758 | 0.420695919 | 0.673977141 | 0.951961 |
| 1.091103549 | -0.42067753 | 0.673990571 | 0.951961 |
| 1.15312168 | -0.420669341 | 0.673996552 | 0.951961 |
| 0.48597905 | 0.42065363 | 0.674008026 | 0.951961 |
| 0.398826012 | 0.420649895 | 0.674010754 | 0.951961 |
| 0.381090672 | -0.420623502 | 0.67403003 | 0.951961 |
| 0.245574717 | 0.420593426 | 0.674051995 | 0.951961 |
| 0.213801825 | -0.420515227 | 0.674109108 | 0.951961 |
| 1.668603331 | -0.420461999 | 0.674147985 | 0.951961 |
| 1.628207937 | -0.420447679 | 0.674158444 | 0.951961 |
| 0.733448272 | 0.420389684 | 0.674200803 | 0.951961 |
| 1.592728574 | 0.420353066 | 0.674227549 | 0.951961 |
| 1.587919081 | -0.420306829 | 0.674261322 | 0.951961 |
| 0.349573193 | -0.420290477 | 0.674273266 | 0.951961 |
| 0.201430577 | 0.420276446 | 0.674283515 | 0.951961 |
| 0.677863896 | -0.420242665 | 0.67430819 | 0.951961 |
| 0.06540938 | 0.420235482 | 0.674313437 | 0.951961 |
| 0.222414839 | 0.420210905 | 0.674331389 | 0.951961 |
| 1.038328443 | -0.420209748 | 0.674332234 | 0.951961 |
| 0.129735731 | -0.420207088 | 0.674334177 | 0.951961 |
| 0.119397929 | -0.420132918 | 0.674388356 | 0.951961 |
| 2.078490447 | -0.420118465 | 0.674398914 | 0.951961 |
| 2.634866295 | -0.420091356 | 0.674418717 | 0.951961 |
| 0.714550124 | -0.420061603 | 0.674440452 | 0.951961 |
| 1.572545818 | -0.420015235 | 0.674474324 | 0.951961 |
| 0.237173602 | 0.419952997 | 0.674519791 | 0.951961 |
| 0.41002034 | -0.419946935 | 0.67452422 | 0.951961 |
| 0.268369568 | -0.419939539 | 0.674529622 | 0.951961 |
| 1.159961556 | 0.419868566 | 0.674581472 | 0.951961 |
| 1.024856579 | -0.419868483 | 0.674581533 | 0.951961 |

| | | | |
|---|---|---|---|
| 3.233688055 | -0.419861296 | 0.674586784 | 0.951961 |
| 3.236705515 | -0.41985695 | 0.674589959 | 0.951961 |
| 0.88393791 | -0.419845777 | 0.674598121 | 0.951961 |
| 1.632491065 | -0.419825465 | 0.674612961 | 0.951961 |
| 0.697918357 | -0.419808603 | 0.67462528 | 0.951961 |
| 0.655331411 | 0.419797285 | 0.674633548 | 0.951961 |
| 1.236680882 | 0.419779647 | 0.674646435 | 0.951961 |
| 0.409314072 | 0.419778853 | 0.674647015 | 0.951961 |
| 1.050885157 | -0.419722812 | 0.674687958 | 0.951961 |
| 2.078405102 | -0.419701037 | 0.674703867 | 0.951961 |
| 0.474932256 | -0.419691161 | 0.674711083 | 0.951961 |
| 0.437535337 | 0.419625135 | 0.674759323 | 0.951961 |
| 0.810670245 | -0.419602768 | 0.674775666 | 0.951961 |
| 2.117072315 | -0.419570401 | 0.674799315 | 0.951961 |
| 0.392659117 | -0.419519065 | 0.674836825 | 0.951961 |
| 0.179818596 | 0.419488871 | 0.674858887 | 0.951961 |
| 2.146238134 | 0.419474759 | 0.674869198 | 0.951961 |
| 0.387829833 | -0.419376292 | 0.674941147 | 0.951961 |
| 1.121999392 | -0.419366211 | 0.674948514 | 0.951961 |
| 0.131145936 | 0.419362506 | 0.674951222 | 0.951961 |
| 3.237042465 | 0.419338148 | 0.674969021 | 0.951961 |
| 0.667734487 | -0.419325291 | 0.674978415 | 0.951961 |
| 2.684189165 | -0.419205514 | 0.675065943 | 0.951961 |
| 0.706788289 | -0.419150573 | 0.675106092 | 0.951961 |
| 1.554246592 | 0.41913748 | 0.67511566 | 0.951961 |
| 0.421837715 | -0.419133149 | 0.675118825 | 0.951961 |
| 0.224469243 | -0.419123076 | 0.675126186 | 0.951961 |
| 0.646126144 | -0.419043147 | 0.6751846 | 0.951961 |
| 1.10110132 | 0.418994105 | 0.675220441 | 0.951961 |
| 0.250200399 | -0.418961852 | 0.675244012 | 0.951961 |
| 3.237945713 | 0.418891739 | 0.675295255 | 0.951961 |
| 0.083387331 | 0.418889373 | 0.675296984 | 0.951961 |
| 0.807730062 | 0.418806829 | 0.675357314 | 0.951961 |
| 1.150561841 | -0.418790223 | 0.675369451 | 0.951961 |
| 0.441393719 | -0.418762483 | 0.675389726 | 0.951961 |
| 1.073657767 | 0.418757387 | 0.675393451 | 0.951961 |
| 0.676795545 | -0.418746978 | 0.675401059 | 0.951961 |
| 0.263858827 | 0.418734296 | 0.675410328 | 0.951961 |
| 0.377920677 | 0.418722991 | 0.675418591 | 0.951961 |
| 2.055758974 | 0.418691767 | 0.675441413 | 0.951961 |
| 0.507195679 | 0.41867845 | 0.675451147 | 0.951961 |
| 3.231674501 | 0.418651487 | 0.675470855 | 0.951961 |
| 0.207298859 | 0.418636107 | 0.675482097 | 0.951961 |
| 3.238546891 | 0.418529247 | 0.675560208 | 0.951961 |
| 0.144802412 | -0.41850998 | 0.675574291 | 0.951961 |

| | | | |
| --- | --- | --- | --- |
| 0.511625406 | 0.41850909 | 0.675574942 | 0.951961 |
| 0.152541178 | 0.418449813 | 0.675618273 | 0.951961 |
| 2.6442211 | 0.418370341 | 0.675676368 | 0.951961 |
| 0.242812772 | 0.418363199 | 0.675681589 | 0.951961 |
| 2.128286518 | 0.418349669 | 0.67569148 | 0.951961 |
| 0.373176792 | -0.418324011 | 0.675710237 | 0.951961 |
| 0.283675326 | 0.418271219 | 0.67574883 | 0.951961 |
| 0.194563631 | 0.418249345 | 0.675764821 | 0.951961 |
| 0.149055695 | 0.418185528 | 0.675811476 | 0.951961 |
| 1.139230841 | -0.418183626 | 0.675812867 | 0.951961 |
| 1.578315376 | -0.418145475 | 0.675840758 | 0.951961 |
| 0.380644384 | 0.418083453 | 0.675886103 | 0.951961 |
| 0.209442188 | 0.418074793 | 0.675892434 | 0.951961 |
| 3.233004464 | 0.418057328 | 0.675905203 | 0.951961 |
| 0.195215733 | -0.418023791 | 0.675929723 | 0.951961 |
| 0.083741723 | 0.417984046 | 0.675958781 | 0.951961 |
| 0.356649502 | -0.417981079 | 0.675960951 | 0.951961 |
| 2.065638777 | 0.417976878 | 0.675964023 | 0.951961 |
| 1.517599985 | -0.417968189 | 0.675970375 | 0.951961 |
| 2.106394587 | -0.417949697 | 0.675983896 | 0.951961 |
| 2.106394587 | -0.417949697 | 0.675983896 | 0.951961 |
| 0.909922088 | -0.417924975 | 0.676001972 | 0.951961 |
| 2.060913798 | 0.417899238 | 0.676020789 | 0.951961 |
| 0.243154955 | -0.417871727 | 0.676040905 | 0.951961 |
| 0.091856431 | -0.417856539 | 0.67605201 | 0.951961 |
| 2.678269043 | -0.417838927 | 0.676064887 | 0.951961 |
| 0.116896679 | -0.417825484 | 0.676074717 | 0.951961 |
| 0.811864873 | 0.417761621 | 0.676121414 | 0.951961 |
| 2.064364792 | -0.41774876 | 0.676130818 | 0.951961 |
| 0.780448748 | -0.417740233 | 0.676137053 | 0.951961 |
| 2.078368139 | 0.417708997 | 0.676159894 | 0.951961 |
| 0.594107439 | 0.417706353 | 0.676161827 | 0.951961 |
| 1.003423449 | 0.417706113 | 0.676162002 | 0.951961 |
| 1.472808388 | 0.417590489 | 0.676246552 | 0.951961 |
| 0.511265034 | -0.417589937 | 0.676246955 | 0.951961 |
| 0.325502219 | 0.417585429 | 0.676250252 | 0.951961 |
| 0.205987612 | -0.417555115 | 0.67627242 | 0.951961 |
| 0.597569592 | 0.417532674 | 0.67628883 | 0.951961 |
| 0.653353302 | -0.417528319 | 0.676292015 | 0.951961 |
| 0.501292102 | -0.417512017 | 0.676303936 | 0.951961 |
| 1.11850644 | -0.417471373 | 0.676333659 | 0.951961 |
| 0.309755368 | 0.417458143 | 0.676343334 | 0.951961 |
| 0.610838756 | -0.417454536 | 0.676345972 | 0.951961 |
| 1.521048593 | 0.417452739 | 0.676347286 | 0.951961 |
| 0.581163028 | -0.417410946 | 0.67637785 | 0.951961 |

| | | | |
|---|---|---|---|
| 2.033398302 | 0.417398501 | 0.676386951 | 0.951961 |
| 0.9620707 | 0.417358685 | 0.676416069 | 0.951961 |
| 1.65263092 | -0.41735746 | 0.676416966 | 0.951961 |
| 0.094570368 | -0.417252303 | 0.676493872 | 0.951961 |
| 0.467312784 | -0.417219048 | 0.676518194 | 0.951961 |
| 0.457258611 | -0.417205508 | 0.676528097 | 0.951961 |
| 0.785936457 | 0.417200573 | 0.676531706 | 0.951961 |
| 1.02754682 | 0.417183565 | 0.676544146 | 0.951961 |
| 0.419802355 | 0.417170527 | 0.676553681 | 0.951961 |
| 0.278157294 | -0.417152184 | 0.676567098 | 0.951961 |
| 0.087596074 | 0.417052671 | 0.676639882 | 0.951984178 |
| 2.666411538 | -0.417005591 | 0.676674318 | 0.951984178 |
| 0.478027402 | 0.416943718 | 0.676719575 | 0.951984178 |
| 0.167693143 | -0.416940113 | 0.676722212 | 0.951984178 |
| 1.589663676 | 0.41689728 | 0.676753543 | 0.951984178 |
| 0.116600332 | -0.416855286 | 0.676784261 | 0.951984178 |
| 2.691028681 | -0.416853402 | 0.676785639 | 0.951984178 |
| 0.503397851 | -0.416797033 | 0.676826873 | 0.951984178 |
| 0.165666389 | 0.416728796 | 0.676876789 | 0.951984178 |
| 0.393706439 | 0.416709365 | 0.676891004 | 0.951984178 |
| 1.04795974 | 0.416608191 | 0.676965017 | 0.951984178 |
| 2.022375593 | 0.416607789 | 0.676965311 | 0.951984178 |
| 0.39310068 | 0.41657138 | 0.676991947 | 0.951984178 |
| 1.563358298 | 0.416547324 | 0.677009546 | 0.951984178 |
| 0.101637626 | 0.416546783 | 0.677009941 | 0.951984178 |
| 3.232662681 | 0.416536116 | 0.677017745 | 0.951984178 |
| 0.154855703 | 0.416531093 | 0.67702142 | 0.951984178 |
| 0.523520404 | -0.41652852 | 0.677023303 | 0.951984178 |
| 0.375351536 | -0.41649264 | 0.677049552 | 0.951984178 |
| 1.60768346 | 0.416467971 | 0.6770676 | 0.951984178 |
| 0.347088967 | -0.4164359 | 0.677091063 | 0.951984178 |
| 2.650377479 | -0.416396718 | 0.677119729 | 0.951984178 |
| 1.633282309 | -0.416382957 | 0.677129797 | 0.951984178 |
| 0.217281031 | 0.416331456 | 0.677167477 | 0.951984178 |
| 1.628871888 | -0.416303956 | 0.677187598 | 0.951984178 |
| 0.30966213 | -0.416297467 | 0.677192346 | 0.951984178 |
| 0.709516277 | 0.416262897 | 0.67721764 | 0.95198682 |
| 0.99532724 | 0.416205724 | 0.677259471 | 0.951998092 |
| 2.64229279 | -0.416187935 | 0.677272488 | 0.951998092 |
| 0.132702224 | -0.416120712 | 0.677321675 | 0.952034317 |
| 3.236071038 | -0.416070409 | 0.677358483 | 0.95205314 |
| 1.554134978 | -0.415975527 | 0.677427911 | 0.952068165 |
| 0.814103916 | 0.41597159 | 0.677430792 | 0.952068165 |
| 2.079761049 | 0.415959797 | 0.677439422 | 0.952068165 |
| 1.568129199 | 0.415846524 | 0.677522312 | 0.952127677 |

| | | | |
| --- | --- | --- | --- |
| 1.672805979 | 0.415837928 | 0.677528603 | 0.952127677 |
| 0.284508946 | 0.415799246 | 0.67755691 | 0.952134547 |
| 0.152019507 | 0.415706786 | 0.677624575 | 0.952165885 |
| 0.702776576 | -0.415704773 | 0.677626048 | 0.952165885 |
| 0.315213506 | -0.415615308 | 0.677691523 | 0.95222382 |
| 0.33299587 | 0.415584433 | 0.677714119 | 0.95222382 |
| 0.31987273 | -0.415500945 | 0.677775223 | 0.952276765 |
| 0.76468811 | -0.415320642 | 0.677907192 | 0.952399051 |
| 1.130446903 | 0.415318024 | 0.677909108 | 0.952399051 |
| 1.385723713 | -0.415233513 | 0.677970968 | 0.952405711 |
| 0.095879442 | 0.415161245 | 0.678023867 | 0.952405711 |
| 2.658384549 | -0.415142036 | 0.678037929 | 0.952405711 |
| 0.496444577 | -0.415137541 | 0.678041219 | 0.952405711 |
| 0.271098733 | 0.415105826 | 0.678064435 | 0.952405711 |
| 0.783541098 | -0.415068832 | 0.678091516 | 0.952405711 |
| 0.638948996 | 0.415033267 | 0.67811755 | 0.952405711 |
| 1.083876408 | 0.415014787 | 0.678131078 | 0.952405711 |
| 0.172571486 | -0.415008765 | 0.678135486 | 0.952405711 |
| 0.30581256 | 0.414991539 | 0.678148097 | 0.952405711 |
| 0.125715669 | -0.414907784 | 0.678209411 | 0.952458922 |
| 0.592140348 | 0.41483518 | 0.678262564 | 0.952500668 |
| 3.234320067 | 0.414717301 | 0.678348866 | 0.952535313 |
| 3.232670119 | 0.414690188 | 0.678368716 | 0.952535313 |
| 3.238421936 | 0.414683366 | 0.678373711 | 0.952535313 |
| 1.054226392 | -0.414670104 | 0.67838342 | 0.952535313 |
| 1.054226392 | -0.414670104 | 0.67838342 | 0.952535313 |
| 1.054226392 | -0.414670104 | 0.67838342 | 0.952535313 |
| 2.667658167 | 0.414641485 | 0.678404374 | 0.952535313 |
| 0.101530858 | -0.41460479 | 0.678431241 | 0.952540141 |
| 0.603968506 | -0.414512359 | 0.678498917 | 0.952602265 |
| 2.043284542 | -0.414438333 | 0.678553121 | 0.952645469 |
| 2.05853368 | 0.414390397 | 0.678588221 | 0.952646541 |
| 2.625057795 | 0.414373292 | 0.678600746 | 0.952646541 |
| 3.232672099 | 0.414200177 | 0.678727512 | 0.952791603 |
| 1.195156105 | -0.414124514 | 0.67878292 | 0.952836486 |
| 2.773356185 | 0.414087881 | 0.678809748 | 0.952841248 |
| 0.153833553 | 0.414045695 | 0.678840642 | 0.952845283 |
| 1.06102835 | -0.413996934 | 0.678876353 | 0.952845283 |
| 0.303110675 | 0.413987953 | 0.67888293 | 0.952845283 |
| 1.031334428 | -0.413725458 | 0.67907518 | 0.952985115 |
| 0.446601265 | 0.413723875 | 0.67907634 | 0.952985115 |
| 0.16759726 | -0.41371006 | 0.679086458 | 0.952985115 |
| 2.168753359 | 0.413572645 | 0.67918711 | 0.952985115 |
| 2.708182786 | -0.413520298 | 0.679225454 | 0.952985115 |
| 1.018487487 | -0.413483157 | 0.67925266 | 0.952985115 |

| | | | |
|---|---|---|---|
| 1.991111776 | -0.413456681 | 0.679272054 | 0.952985115 |
| 0.546341701 | 0.413448437 | 0.679278093 | 0.952985115 |
| 2.668462062 | 0.413424448 | 0.679295666 | 0.952985115 |
| 2.623226108 | 0.413399295 | 0.679314091 | 0.952985115 |
| 0.52312191 | -0.413388318 | 0.679322133 | 0.952985115 |
| 0.408031745 | -0.413360218 | 0.679342717 | 0.952985115 |
| 2.076074881 | 0.413352621 | 0.679348282 | 0.952985115 |
| 0.116253807 | -0.413313934 | 0.679376622 | 0.952985115 |
| 2.041960313 | 0.413260949 | 0.679415437 | 0.952985115 |
| 0.42915148 | -0.41325766 | 0.679417847 | 0.952985115 |
| 2.096521664 | -0.413238344 | 0.679431997 | 0.952985115 |
| 2.667307643 | 0.413216683 | 0.679447866 | 0.952985115 |
| 0.101971569 | 0.413210328 | 0.679452522 | 0.952985115 |
| 0.377811087 | 0.413140653 | 0.679503566 | 0.952985115 |
| 0.254347731 | -0.413134436 | 0.679508121 | 0.952985115 |
| 0.134919888 | 0.413114724 | 0.679522562 | 0.952985115 |
| 0.690314702 | 0.413086191 | 0.679543467 | 0.952985115 |
| 0.485086176 | 0.413069998 | 0.67955533 | 0.952985115 |
| 0.142845111 | -0.413051976 | 0.679568533 | 0.952985115 |
| 2.682850674 | -0.412820522 | 0.679738115 | 0.953050604 |
| 0.615632667 | -0.412811227 | 0.679744926 | 0.953050604 |
| 2.144489116 | 0.412806083 | 0.679748694 | 0.953050604 |
| 1.198570814 | -0.412802541 | 0.679751289 | 0.953050604 |
| 0.646551511 | -0.412702994 | 0.679824231 | 0.953050604 |
| 1.255512235 | -0.412676583 | 0.679843583 | 0.953050604 |
| 0.806622111 | 0.412574414 | 0.679918451 | 0.953050604 |
| 2.137554233 | -0.412568983 | 0.67992243 | 0.953050604 |
| 0.15842579 | -0.412534916 | 0.679947394 | 0.953050604 |
| 0.169955662 | 0.412528134 | 0.679952364 | 0.953050604 |
| 3.238441996 | -0.412525188 | 0.679954523 | 0.953050604 |
| 0.399826744 | 0.412509185 | 0.67996625 | 0.953050604 |
| 0.389848233 | -0.412488722 | 0.679981246 | 0.953050604 |
| 0.605831058 | -0.412439237 | 0.680017509 | 0.953050604 |
| 1.041563883 | 0.412397643 | 0.68004799 | 0.953050604 |
| 2.656119046 | 0.412392975 | 0.680051411 | 0.953050604 |
| 0.528962302 | -0.412362843 | 0.680073494 | 0.953050604 |
| 0.204243646 | 0.412348155 | 0.680084258 | 0.953050604 |
| 2.686301918 | 0.412221636 | 0.68017698 | 0.953050604 |
| 3.232225932 | 0.412200283 | 0.68019263 | 0.953050604 |
| 0.308099319 | -0.412166839 | 0.680217141 | 0.953050604 |
| 2.675291095 | 0.412114495 | 0.680255505 | 0.953050604 |
| 2.0994381 | 0.41208942 | 0.680273883 | 0.953050604 |
| 2.0994381 | 0.41208942 | 0.680273883 | 0.953050604 |
| 2.0994381 | 0.41208942 | 0.680273883 | 0.953050604 |
| 0.290477592 | 0.412083178 | 0.680278458 | 0.953050604 |

| | | | |
|---|---|---|---|
| 2.678214699 | 0.411972536 | 0.680359554 | 0.953050604 |
| 0.819905429 | -0.411963827 | 0.680365937 | 0.953050604 |
| 0.853040391 | -0.411954818 | 0.68037254 | 0.953050604 |
| 0.123921477 | 0.411949041 | 0.680376775 | 0.953050604 |
| 3.236070958 | 0.41194323 | 0.680381034 | 0.953050604 |
| 1.720229833 | -0.411906844 | 0.680407704 | 0.953050604 |
| 0.186621901 | -0.411873893 | 0.680431857 | 0.953050604 |
| 3.235895891 | -0.411849259 | 0.680449914 | 0.953050604 |
| 3.237274251 | -0.411806344 | 0.680481371 | 0.953050604 |
| 1.147829903 | 0.411750784 | 0.680522098 | 0.953050604 |
| 0.616623115 | 0.411743208 | 0.680527652 | 0.953050604 |
| 1.620103548 | 0.411731994 | 0.680535872 | 0.953050604 |
| 0.185245318 | 0.41172811 | 0.680538719 | 0.953050604 |
| 2.174410648 | -0.411708819 | 0.68055286 | 0.953050604 |
| 0.525962004 | -0.411645526 | 0.680599258 | 0.953065586 |
| 0.389124818 | 0.411597665 | 0.680634344 | 0.953065586 |
| 2.070657591 | -0.411540894 | 0.680675962 | 0.953065586 |
| 2.681256391 | -0.411534594 | 0.68068058 | 0.953065586 |
| 0.361675821 | 0.411492615 | 0.680711355 | 0.953065586 |
| 0.555093444 | -0.411426205 | 0.680760042 | 0.953065586 |
| 0.081947809 | 0.411404924 | 0.680775644 | 0.953065586 |
| 2.113835621 | 0.411379927 | 0.68079397 | 0.953065586 |
| 2.644152929 | -0.411378734 | 0.680794845 | 0.953065586 |
| 0.595618631 | 0.411337936 | 0.680824756 | 0.953065586 |
| 3.23142935 | -0.411286396 | 0.680862543 | 0.953065586 |
| 0.54224304 | -0.411279931 | 0.680867283 | 0.953065586 |
| 0.459646234 | 0.411278556 | 0.680868292 | 0.953065586 |
| 0.510941678 | 0.411172307 | 0.680946193 | 0.953118614 |
| 0.269650468 | -0.411161821 | 0.680953882 | 0.953118614 |
| 3.23358396 | 0.41113097 | 0.680976502 | 0.953118614 |
| 1.126437962 | -0.411085115 | 0.681010124 | 0.953132862 |
| 0.752833425 | 0.411020616 | 0.681057418 | 0.953142126 |
| 0.5501399 | -0.411011343 | 0.681064217 | 0.953142126 |
| 0.783046319 | -0.41094553 | 0.681112476 | 0.953142126 |
| 0.114973392 | -0.410921139 | 0.681130362 | 0.953142126 |
| 1.63516487 | 0.410914522 | 0.681135214 | 0.953142126 |
| 0.370319203 | -0.410870872 | 0.681167222 | 0.953142126 |
| 2.111064024 | -0.410835827 | 0.681192921 | 0.953142126 |
| 0.158979239 | -0.410774635 | 0.681237794 | 0.953142126 |
| 0.515674995 | -0.410768903 | 0.681241997 | 0.953142126 |
| 2.116696764 | -0.410756391 | 0.681251173 | 0.953142126 |
| 1.578489984 | -0.410652518 | 0.681327349 | 0.953215902 |
| 0.078828034 | -0.410524961 | 0.681420897 | 0.953313978 |
| 1.65062277 | 0.410485688 | 0.6814497 | 0.953321471 |
| 0.67520108 | 0.410357122 | 0.681543995 | 0.953365986 |

| | | | |
| --- | --- | --- | --- |
| 0.663595386 | -0.410261318 | 0.681614265 | 0.953365986 |
| 0.241379974 | -0.410253301 | 0.681620145 | 0.953365986 |
| 0.276643505 | 0.410253076 | 0.68162031 | 0.953365986 |
| 1.598233987 | -0.410239787 | 0.681630057 | 0.953365986 |
| 0.297153626 | -0.410190743 | 0.681666031 | 0.953365986 |
| 0.126627646 | -0.410041432 | 0.681775555 | 0.953365986 |
| 0.166404927 | 0.410013781 | 0.681795838 | 0.953365986 |
| 0.239637299 | 0.410000528 | 0.68180556 | 0.953365986 |
| 0.183952666 | -0.409871357 | 0.681900318 | 0.953365986 |
| 0.278007413 | 0.409863788 | 0.681905871 | 0.953365986 |
| 0.140402092 | 0.409827387 | 0.681932575 | 0.953365986 |
| 1.142757664 | 0.409804251 | 0.681949548 | 0.953365986 |
| 1.620211069 | 0.409774539 | 0.681971345 | 0.953365986 |
| 0.672784981 | 0.409773734 | 0.681971936 | 0.953365986 |
| 0.178759167 | 0.409739875 | 0.681996776 | 0.953365986 |
| 0.225416959 | -0.409689728 | 0.682033566 | 0.953365986 |
| 0.584759653 | -0.409686803 | 0.682035712 | 0.953365986 |
| 0.469664179 | 0.409665142 | 0.682051604 | 0.953365986 |
| 0.445881991 | -0.409661142 | 0.682054539 | 0.953365986 |
| 2.10494149 | -0.409658815 | 0.682056246 | 0.953365986 |
| 3.237465838 | 0.40954253 | 0.682141562 | 0.953365986 |
| 3.237465838 | 0.40954253 | 0.682141562 | 0.953365986 |
| 3.237465838 | 0.40954253 | 0.682141562 | 0.953365986 |
| 3.237465838 | 0.40954253 | 0.682141562 | 0.953365986 |
| 0.175692141 | 0.40954235 | 0.682141694 | 0.953365986 |
| 0.399281127 | -0.409529122 | 0.682151399 | 0.953365986 |
| 1.053330877 | 0.409492166 | 0.682178515 | 0.953365986 |
| 2.124038525 | 0.409393295 | 0.682251059 | 0.953365986 |
| 0.367822477 | -0.409330983 | 0.682296781 | 0.953365986 |
| 2.092821816 | -0.409326835 | 0.682299825 | 0.953365986 |
| 0.121701242 | 0.409309838 | 0.682312297 | 0.953365986 |
| 0.483735474 | -0.409264621 | 0.682345476 | 0.953365986 |
| 0.87819355 | 0.409252441 | 0.682354413 | 0.953365986 |
| 0.265389287 | 0.409249542 | 0.682356541 | 0.953365986 |
| 1.119645069 | -0.409245799 | 0.682359287 | 0.953365986 |
| 0.110141579 | -0.40923396 | 0.682367975 | 0.953365986 |
| 0.237757501 | -0.409146239 | 0.682432345 | 0.953365986 |
| 0.11508472 | -0.409138976 | 0.682437674 | 0.953365986 |
| 1.186238331 | 0.409102656 | 0.682464327 | 0.953365986 |
| 2.060007978 | 0.40909419 | 0.68247054 | 0.953365986 |
| 1.56425106 | -0.409034799 | 0.682514124 | 0.953365986 |
| 1.14347502 | 0.409010653 | 0.682531843 | 0.953365986 |
| 2.694400276 | 0.408972053 | 0.682560171 | 0.953365986 |
| 0.740871102 | -0.408942423 | 0.682581916 | 0.953365986 |
| 2.124971177 | 0.408941998 | 0.682582227 | 0.953365986 |

| | | | |
|---|---|---|---|
| 1.256894677 | -0.408940133 | 0.682583596 | 0.953365986 |
| 3.232478931 | 0.408900749 | 0.6826125 | 0.953373605 |
| 1.152589755 | -0.408821659 | 0.682670544 | 0.953421922 |
| 0.644524041 | -0.408730924 | 0.682737137 | 0.953450828 |
| 0.411886992 | -0.408729554 | 0.682738143 | 0.953450828 |
| 2.286173216 | -0.408546125 | 0.682872775 | 0.953504562 |
| 0.191659681 | -0.408540703 | 0.682876754 | 0.953504562 |
| 0.592268852 | 0.408496775 | 0.682908998 | 0.953504562 |
| 0.552736294 | 0.408486429 | 0.682916592 | 0.953504562 |
| 0.18937141 | -0.408462782 | 0.682933949 | 0.953504562 |
| 0.531397944 | -0.408455397 | 0.68293937 | 0.953504562 |
| 0.325022534 | -0.408453472 | 0.682940783 | 0.953504562 |
| 3.228056216 | 0.408303676 | 0.683050741 | 0.953625335 |
| 0.327945238 | 0.408247645 | 0.683091872 | 0.953650014 |
| 3.230840405 | -0.408079609 | 0.68321523 | 0.95378948 |
| 0.287305162 | 0.408019634 | 0.68325926 | 0.953818197 |
| 3.230259264 | -0.407914007 | 0.683336809 | 0.953893702 |
| 0.699793541 | -0.407608476 | 0.68356114 | 0.95393918 |
| 1.151508408 | -0.407592877 | 0.683572594 | 0.95393918 |
| 2.099941025 | -0.407583764 | 0.683579286 | 0.95393918 |
| 0.742897414 | 0.407567193 | 0.683591454 | 0.95393918 |
| 3.230731352 | 0.40753569 | 0.683614587 | 0.95393918 |
| 0.110557085 | 0.407514603 | 0.683630071 | 0.95393918 |
| 1.123989434 | 0.407507158 | 0.683635538 | 0.95393918 |
| 0.32481585 | -0.4074845 | 0.683652176 | 0.95393918 |
| 2.107896399 | 0.407436311 | 0.683687563 | 0.95393918 |
| 0.360106 | 0.407332744 | 0.683763617 | 0.95393918 |
| 0.321997278 | -0.407270917 | 0.683809021 | 0.95393918 |
| 0.094277898 | 0.407200835 | 0.683860488 | 0.95393918 |
| 3.227350222 | -0.407178227 | 0.683877092 | 0.95393918 |
| 0.402797147 | 0.407119458 | 0.683920253 | 0.95393918 |
| 1.64015438 | 0.407118876 | 0.68392068 | 0.95393918 |
| 2.172012633 | -0.407071326 | 0.683955603 | 0.95393918 |
| 0.75406593 | 0.406981283 | 0.684021735 | 0.95393918 |
| 1.115332969 | -0.406915744 | 0.684069872 | 0.95393918 |
| 0.391274449 | -0.406908685 | 0.684075057 | 0.95393918 |
| 3.23084543 | 0.406906677 | 0.684076532 | 0.95393918 |
| 3.235514172 | -0.406897055 | 0.684083599 | 0.95393918 |
| 1.125087787 | 0.406841211 | 0.684124617 | 0.95393918 |
| 0.396070487 | -0.406836019 | 0.68412843 | 0.95393918 |
| 1.648479282 | 0.406807945 | 0.684149051 | 0.95393918 |
| 2.720845688 | 0.406772467 | 0.684175111 | 0.95393918 |
| 0.83585255 | 0.406751544 | 0.684190479 | 0.95393918 |
| 3.234898998 | -0.40669134 | 0.684234702 | 0.95393918 |
| 0.470083616 | -0.406678709 | 0.68424398 | 0.95393918 |

| | | | |
|---|---|---|---|
| 0.115309411 | 0.406646764 | 0.684267446 | 0.95393918 |
| 1.617337705 | -0.406644525 | 0.68426909 | 0.95393918 |
| 2.637819401 | 0.406595159 | 0.684305353 | 0.95393918 |
| 0.580933958 | -0.406548524 | 0.684339611 | 0.95393918 |
| 0.095023904 | 0.40654058 | 0.684345447 | 0.95393918 |
| 0.157013681 | 0.406518214 | 0.684361877 | 0.95393918 |
| 0.568774012 | -0.406483811 | 0.684387149 | 0.95393918 |
| 1.618712554 | 0.406468113 | 0.684398682 | 0.95393918 |
| 1.205552976 | 0.40646782 | 0.684398897 | 0.95393918 |
| 2.66211406 | -0.406466648 | 0.684399758 | 0.95393918 |
| 0.554473774 | -0.406462587 | 0.684402741 | 0.95393918 |
| 0.31500308 | 0.406363099 | 0.684475829 | 0.95393918 |
| 0.579500654 | -0.406251277 | 0.684557981 | 0.95393918 |
| 0.579500654 | -0.406251277 | 0.684557981 | 0.95393918 |
| 0.579500654 | -0.406251277 | 0.684557981 | 0.95393918 |
| 0.266258288 | -0.406213357 | 0.68458584 | 0.95393918 |
| 3.238436623 | -0.406202863 | 0.684593551 | 0.95393918 |
| 1.134553935 | 0.406193369 | 0.684600526 | 0.95393918 |
| 0.247234861 | -0.406163978 | 0.68462212 | 0.95393918 |
| 1.381256268 | 0.406150706 | 0.684631871 | 0.95393918 |
| 0.564295082 | -0.406093902 | 0.684673606 | 0.95393918 |
| 0.65572182 | -0.406091976 | 0.684675021 | 0.95393918 |
| 2.125359921 | -0.406087226 | 0.684678512 | 0.95393918 |
| 0.312092339 | -0.406072352 | 0.684689439 | 0.95393918 |
| 1.512285538 | 0.406066634 | 0.684693641 | 0.95393918 |
| 2.705478309 | -0.406063046 | 0.684696277 | 0.95393918 |
| 1.236510474 | -0.406047915 | 0.684707395 | 0.95393918 |
| 0.438577731 | -0.405946559 | 0.684781867 | 0.95393918 |
| 2.511199891 | 0.405902668 | 0.684814118 | 0.95393918 |
| 0.836768345 | 0.405893578 | 0.684820797 | 0.95393918 |
| 0.286728537 | -0.405881481 | 0.684829686 | 0.95393918 |
| 0.107068323 | -0.405839877 | 0.684860257 | 0.95393918 |
| 0.153689829 | 0.405833721 | 0.68486478 | 0.95393918 |
| 1.639834524 | -0.405799272 | 0.684890093 | 0.95393918 |
| 0.219812612 | 0.405783521 | 0.684901668 | 0.95393918 |
| 0.487722033 | 0.405773729 | 0.684908863 | 0.95393918 |
| 2.677348047 | -0.405764355 | 0.684915752 | 0.95393918 |
| 0.998500804 | 0.405732978 | 0.684938809 | 0.95393918 |
| 0.287265281 | 0.405706536 | 0.68495824 | 0.95393918 |
| 0.228353985 | 0.405697555 | 0.684964839 | 0.95393918 |
| 0.370218937 | 0.405589699 | 0.685044099 | 0.953980335 |
| 0.649529512 | -0.405585773 | 0.685046984 | 0.953980335 |
| 1.111272692 | -0.405544381 | 0.685077403 | 0.953980335 |
| 0.928965451 | 0.405529629 | 0.685088244 | 0.953980335 |
| 0.235045641 | 0.405449928 | 0.685146817 | 0.954029224 |

| | | | |
|---|---|---|---|
| 2.72503199 | 0.405405608 | 0.68517939 | 0.954039322 |
| 2.656396738 | -0.405346358 | 0.685222935 | 0.954039322 |
| 0.259647532 | 0.405344277 | 0.685224465 | 0.954039322 |
| 0.118739769 | 0.405206289 | 0.685325883 | 0.954142985 |
| 2.087572808 | 0.405139601 | 0.685374899 | 0.954142985 |
| 0.464183856 | -0.405043402 | 0.685445608 | 0.954142985 |
| 0.271224497 | 0.405042294 | 0.685446422 | 0.954142985 |
| 1.086004558 | -0.404951739 | 0.685512986 | 0.954142985 |
| 0.620706144 | 0.404923213 | 0.685533955 | 0.954142985 |
| 2.111642169 | 0.40492205 | 0.685534809 | 0.954142985 |
| 2.670044941 | -0.404911921 | 0.685542255 | 0.954142985 |
| 0.704045496 | 0.404876385 | 0.685568378 | 0.954142985 |
| 0.72859299 | 0.404875255 | 0.685569208 | 0.954142985 |
| 0.390400888 | -0.404731222 | 0.68567509 | 0.954142985 |
| 3.23812902 | 0.404610199 | 0.68576406 | 0.954142985 |
| 1.154172223 | -0.404561952 | 0.685799531 | 0.954142985 |
| 0.325951246 | -0.404561009 | 0.685800224 | 0.954142985 |
| 0.268009001 | -0.4045596 | 0.68580126 | 0.954142985 |
| 0.707741001 | 0.404546027 | 0.685811239 | 0.954142985 |
| 1.624947602 | 0.404538694 | 0.68581663 | 0.954142985 |
| 2.098988345 | -0.404527753 | 0.685824674 | 0.954142985 |
| 3.238645208 | -0.404467312 | 0.68586911 | 0.954142985 |
| 0.460728281 | 0.404395592 | 0.685921841 | 0.954142985 |
| 0.284993635 | -0.40438636 | 0.685928629 | 0.954142985 |
| 0.585600325 | 0.404381678 | 0.685932071 | 0.954142985 |
| 0.519465547 | 0.404353828 | 0.685952548 | 0.954142985 |
| 1.122904645 | 0.404337161 | 0.685964803 | 0.954142985 |
| 0.414165317 | 0.404279037 | 0.686007539 | 0.954142985 |
| 3.227094058 | 0.404197122 | 0.68606777 | 0.954142985 |
| 0.268529278 | 0.404189503 | 0.686073372 | 0.954142985 |
| 0.572175711 | -0.40416704 | 0.68608989 | 0.954142985 |
| 0.641011094 | 0.404163564 | 0.686092446 | 0.954142985 |
| 0.696196834 | -0.404145947 | 0.686105399 | 0.954142985 |
| 1.140326681 | 0.404137558 | 0.686111568 | 0.954142985 |
| 0.132989513 | -0.404134651 | 0.686113705 | 0.954142985 |
| 2.679884363 | -0.404129093 | 0.686117792 | 0.954142985 |
| 1.661079819 | -0.40409746 | 0.686141053 | 0.954142985 |
| 0.17726603 | -0.404096203 | 0.686141977 | 0.954142985 |
| 0.092129122 | 0.404064862 | 0.686165023 | 0.954142985 |
| 1.393647689 | -0.404061877 | 0.686167218 | 0.954142985 |
| 0.280728047 | 0.403933345 | 0.686261735 | 0.95417457 |
| 0.869812513 | 0.403922426 | 0.686269765 | 0.95417457 |
| 0.399161963 | 0.403898049 | 0.686287691 | 0.95417457 |
| 0.202132694 | -0.403888634 | 0.686294615 | 0.95417457 |
| 1.506897023 | -0.403871421 | 0.686307273 | 0.95417457 |

| | | | |
|---|---|---|---|
| 0.085026937 | -0.40375017 | 0.686396443 | 0.954231652 |
| 0.128329099 | -0.403734679 | 0.686407835 | 0.954231652 |
| 1.686144995 | -0.403558801 | 0.686537187 | 0.954231652 |
| 2.693747358 | -0.403410676 | 0.686646134 | 0.954231652 |
| 1.68072906 | 0.403370193 | 0.686675911 | 0.954231652 |
| 0.395827494 | 0.403341588 | 0.686696951 | 0.954231652 |
| 0.372506236 | 0.403316209 | 0.686715619 | 0.954231652 |
| 3.235568362 | -0.403308583 | 0.686721229 | 0.954231652 |
| 2.097173102 | 0.403299063 | 0.686728231 | 0.954231652 |
| 0.984138208 | -0.403248188 | 0.686765654 | 0.954231652 |
| 0.08492318 | 0.40324648 | 0.686766909 | 0.954231652 |
| 1.679833875 | 0.403211307 | 0.686792783 | 0.954231652 |
| 2.055564457 | 0.403188616 | 0.686809474 | 0.954231652 |
| 0.20955156 | 0.403085202 | 0.686885546 | 0.954231652 |
| 0.477927971 | -0.40307166 | 0.686895508 | 0.954231652 |
| 0.316468252 | -0.403065273 | 0.686900207 | 0.954231652 |
| 0.367037041 | -0.403039095 | 0.686919464 | 0.954231652 |
| 0.183826495 | -0.403029052 | 0.686926852 | 0.954231652 |
| 0.880880249 | 0.403008942 | 0.686941646 | 0.954231652 |
| 2.036096325 | -0.402985585 | 0.686958829 | 0.954231652 |
| 0.357743951 | -0.402975991 | 0.686965887 | 0.954231652 |
| 1.139566391 | -0.40295469 | 0.686981557 | 0.954231652 |
| 3.231460625 | -0.40292845 | 0.687000861 | 0.954231652 |
| 0.312089802 | 0.402897513 | 0.687023621 | 0.954231652 |
| 0.437961149 | 0.402820148 | 0.687080538 | 0.954231652 |
| 0.399366136 | -0.402799357 | 0.687095834 | 0.954231652 |
| 1.648083318 | -0.402783791 | 0.687107286 | 0.954231652 |
| 0.31819765 | 0.402764137 | 0.687121746 | 0.954231652 |
| 2.062042568 | 0.402727382 | 0.687148788 | 0.954231652 |
| 1.531934519 | -0.402725118 | 0.687150454 | 0.954231652 |
| 0.450937177 | 0.402713706 | 0.68715885 | 0.954231652 |
| 2.098028649 | 0.402690661 | 0.687175805 | 0.954231652 |
| 0.726998442 | 0.402674563 | 0.687187649 | 0.954231652 |
| 0.661769476 | -0.402655784 | 0.687201466 | 0.954231652 |
| 0.13813561 | 0.402652818 | 0.687203648 | 0.954231652 |
| 2.081817433 | -0.402648108 | 0.687207114 | 0.954231652 |
| 0.471577809 | -0.402619386 | 0.687228246 | 0.954231652 |
| 2.081667109 | 0.402593471 | 0.687247314 | 0.954231652 |
| 1.112906588 | 0.402571269 | 0.68726365 | 0.954231652 |
| 2.134984688 | 0.402459074 | 0.687346202 | 0.954299963 |
| 1.63544501 | 0.402440605 | 0.687359792 | 0.954299963 |
| 0.519886646 | 0.402349764 | 0.687426636 | 0.954341938 |
| 1.106705595 | -0.402321538 | 0.687447406 | 0.954341938 |
| 1.038557328 | -0.402258333 | 0.687493916 | 0.954341938 |
| 0.263795449 | 0.402249605 | 0.687500338 | 0.954341938 |

| | | | |
|---|---|---|---|
| 1.213182912 | -0.402217789 | 0.687523751 | 0.954341938 |
| 0.186315579 | -0.402208129 | 0.68753086 | 0.954341938 |
| 1.071451558 | -0.402129254 | 0.687588905 | 0.95435289 |
| 0.081583987 | -0.402107671 | 0.687604788 | 0.95435289 |
| 0.296955864 | 0.402045114 | 0.687650825 | 0.95435289 |
| 1.168441744 | -0.402040143 | 0.687654483 | 0.95435289 |
| 2.062506018 | 0.401929214 | 0.687736122 | 0.95435289 |
| 0.260061705 | 0.4019151 | 0.687746509 | 0.95435289 |
| 0.15947233 | 0.401884972 | 0.687768683 | 0.95435289 |
| 1.586306402 | -0.401815583 | 0.687819753 | 0.95435289 |
| 0.092595383 | -0.401787272 | 0.68784059 | 0.95435289 |
| 0.533893403 | -0.401784028 | 0.687842978 | 0.95435289 |
| 0.577189394 | -0.40177902 | 0.687846664 | 0.95435289 |
| 0.399324396 | -0.401775225 | 0.687849457 | 0.95435289 |
| 0.607059498 | 0.401750451 | 0.687867691 | 0.95435289 |
| 0.755863745 | -0.401713476 | 0.687894905 | 0.95435289 |
| 2.114855048 | -0.40170948 | 0.687897847 | 0.95435289 |
| 0.231515026 | -0.401687108 | 0.687914313 | 0.95435289 |
| 0.438497375 | -0.401599638 | 0.687978696 | 0.954409644 |
| 0.192352028 | -0.40155757 | 0.688009662 | 0.954418136 |
| 0.787723499 | -0.401527539 | 0.688031767 | 0.954418136 |
| 0.202052611 | -0.401474243 | 0.688070998 | 0.954436524 |
| 0.266341108 | 0.40143551 | 0.68809951 | 0.954436524 |
| 2.70910872 | -0.401407114 | 0.688120413 | 0.954436524 |
| 0.864220525 | 0.401374584 | 0.688144359 | 0.954436524 |
| 0.16613135 | -0.401350081 | 0.688162396 | 0.954436524 |
| 0.832375376 | -0.401297307 | 0.688201246 | 0.954457848 |
| 2.707094239 | 0.401218219 | 0.688259468 | 0.954467172 |
| 3.230115992 | 0.401214708 | 0.688262053 | 0.954467172 |
| 2.537376203 | 0.401188804 | 0.688281123 | 0.954467172 |
| 0.381235903 | -0.40116062 | 0.688301872 | 0.954467172 |
| 0.173887407 | -0.401023987 | 0.688402464 | 0.954562686 |
| 0.265651316 | -0.400983453 | 0.688432306 | 0.954562686 |
| 0.361966281 | 0.400889669 | 0.688501356 | 0.954562686 |
| 0.3773186 | 0.400868332 | 0.688517066 | 0.954562686 |
| 1.581229904 | -0.400858224 | 0.688524509 | 0.954562686 |
| 0.361546698 | -0.400815413 | 0.68855603 | 0.954562686 |
| 0.645639032 | 0.400790927 | 0.688574059 | 0.954562686 |
| 1.191478596 | -0.400788844 | 0.688575593 | 0.954562686 |
| 1.04649634 | -0.400780073 | 0.688582051 | 0.954562686 |
| 2.580396615 | 0.400727812 | 0.688620532 | 0.954583484 |
| 0.173054512 | 0.400663139 | 0.688668153 | 0.954597443 |
| 2.665531444 | 0.400650365 | 0.688677559 | 0.954597443 |
| 0.398153142 | -0.400588937 | 0.688722792 | 0.954626978 |
| 0.083959111 | 0.400557657 | 0.688745826 | 0.954626978 |

| | | | |
|---|---|---|---|
| 0.157933068 | -0.400480401 | 0.688802716 | 0.954627926 |
| 0.313679744 | -0.400461801 | 0.688816413 | 0.954627926 |
| 0.703996067 | -0.40045245 | 0.688823299 | 0.954627926 |
| 2.055538557 | 0.400406492 | 0.688857143 | 0.954627926 |
| 0.298953877 | -0.400392568 | 0.688867397 | 0.954627926 |
| 0.589022414 | 0.400365425 | 0.688887386 | 0.954627926 |
| 0.161673656 | 0.400292323 | 0.688941221 | 0.95466999 |
| 0.40952767 | 0.40022288 | 0.688992364 | 0.954685905 |
| 1.131105205 | 0.40015413 | 0.689042998 | 0.954685905 |
| 0.155916182 | 0.400152055 | 0.689044526 | 0.954685905 |
| 0.489715371 | 0.400140309 | 0.689053176 | 0.954685905 |
| 0.236917522 | 0.400111633 | 0.689074297 | 0.954685905 |
| 0.611125479 | 0.400060912 | 0.689111653 | 0.954685905 |
| 0.236240919 | 0.400053554 | 0.689117073 | 0.954685905 |
| 0.534582628 | 0.40001219 | 0.689147538 | 0.954695256 |
| 0.466522412 | 0.399980629 | 0.689170785 | 0.954695256 |
| 0.343350307 | -0.399909863 | 0.689222908 | 0.954734932 |
| 0.921425418 | 0.399762711 | 0.689331298 | 0.954827538 |
| 2.22608135 | 0.399755338 | 0.689336729 | 0.954827538 |
| 0.788196438 | 0.399652439 | 0.689412527 | 0.954891314 |
| 0.613437754 | 0.399629068 | 0.689429744 | 0.954891314 |
| 2.120581905 | -0.399531597 | 0.689501547 | 0.954954918 |
| 0.405036825 | 0.399502963 | 0.689522641 | 0.954954918 |
| 1.605703925 | 0.399439637 | 0.689569293 | 0.954971575 |
| 1.279400825 | 0.399400351 | 0.689598236 | 0.954971575 |
| 1.555153126 | -0.39939099 | 0.689605132 | 0.954971575 |
| 0.333347549 | -0.399306314 | 0.689667516 | 0.954989272 |
| 1.598275662 | 0.399283071 | 0.689684639 | 0.954989272 |
| 0.12883214 | -0.399277999 | 0.689688376 | 0.954989272 |
| 1.23290936 | -0.399235047 | 0.689720022 | 0.955000567 |
| 0.119299968 | -0.39916017 | 0.68977519 | 0.955016703 |
| 0.708907317 | 0.399155468 | 0.689778653 | 0.955016703 |
| 1.627678268 | -0.399024539 | 0.689875123 | 0.955117743 |
| 0.568217981 | -0.398960816 | 0.689922077 | 0.955150225 |
| 0.434223005 | -0.398921902 | 0.689950751 | 0.955157398 |
| 2.163775956 | -0.398876883 | 0.689983923 | 0.955170798 |
| 0.160533602 | -0.398783814 | 0.690052505 | 0.95520248 |
| 1.286332507 | 0.398782061 | 0.690053796 | 0.95520248 |
| 0.269878657 | -0.398748187 | 0.690078758 | 0.955204512 |
| 0.377477213 | -0.398707741 | 0.690108563 | 0.955213249 |
| 0.724652319 | -0.398635277 | 0.690161964 | 0.955239923 |
| 0.306549171 | 0.398617828 | 0.690174823 | 0.955239923 |
| 0.101345974 | -0.398571339 | 0.690209084 | 0.955254823 |
| 0.338388915 | -0.39847684 | 0.690278727 | 0.955281419 |
| 0.490997564 | -0.398472942 | 0.6902816 | 0.955281419 |

| | | | |
|---|---|---|---|
| 0.433925403 | 0.398380761 | 0.690349537 | 0.955281419 |
| 0.862041466 | 0.398318496 | 0.690395428 | 0.955281419 |
| 0.378020483 | 0.398309329 | 0.690402185 | 0.955281419 |
| 0.387184229 | 0.398304765 | 0.690405548 | 0.955281419 |
| 0.405823378 | -0.398217861 | 0.690469601 | 0.955281419 |
| 0.393752553 | -0.398138612 | 0.690528014 | 0.955281419 |
| 0.631916059 | -0.398101249 | 0.690555554 | 0.955281419 |
| 0.741373976 | -0.398089845 | 0.69056396 | 0.955281419 |
| 2.679431762 | 0.397956028 | 0.690662599 | 0.955281419 |
| 2.257504972 | -0.397940501 | 0.690674045 | 0.955281419 |
| 1.569002717 | 0.397916136 | 0.690692005 | 0.955281419 |
| 1.651469501 | 0.397892155 | 0.690709683 | 0.955281419 |
| 0.620097454 | 0.397882172 | 0.690717042 | 0.955281419 |
| 2.70271873 | 0.397873595 | 0.690723365 | 0.955281419 |
| 0.470079365 | 0.397868961 | 0.690726781 | 0.955281419 |
| 1.265710778 | -0.397784337 | 0.690789164 | 0.955281419 |
| 0.297898003 | 0.397742676 | 0.690819876 | 0.955281419 |
| 3.226634945 | 0.397691489 | 0.690857612 | 0.955281419 |
| 1.528416733 | -0.397641375 | 0.690894557 | 0.955281419 |
| 0.334884514 | 0.397604073 | 0.690922057 | 0.955281419 |
| 2.652722954 | 0.397585533 | 0.690935726 | 0.955281419 |
| 0.335729444 | -0.397571348 | 0.690946184 | 0.955281419 |
| 0.147249466 | -0.397560436 | 0.690954229 | 0.955281419 |
| 2.065232328 | -0.397552787 | 0.690959868 | 0.955281419 |
| 0.516625253 | -0.397511514 | 0.690990298 | 0.955281419 |
| 1.158171382 | -0.397458927 | 0.691029069 | 0.955281419 |
| 2.083857772 | 0.397398104 | 0.691073913 | 0.955281419 |
| 0.774476555 | 0.397351531 | 0.691108252 | 0.955281419 |
| 0.17594921 | -0.397326368 | 0.691126805 | 0.955281419 |
| 0.913846569 | -0.397317589 | 0.691133278 | 0.955281419 |
| 0.072035097 | -0.397312058 | 0.691137357 | 0.955281419 |
| 2.66638934 | -0.397301775 | 0.691144939 | 0.955281419 |
| 3.229217683 | -0.397282738 | 0.691158975 | 0.955281419 |
| 0.481405272 | -0.39726506 | 0.69117201 | 0.955281419 |
| 0.177063718 | 0.397261324 | 0.691174765 | 0.955281419 |
| 0.102445063 | -0.397256214 | 0.691178533 | 0.955281419 |
| 0.333956861 | 0.39724092 | 0.691189809 | 0.955281419 |
| 3.232494944 | 0.397216952 | 0.691207482 | 0.955281419 |
| 0.185579312 | -0.397213325 | 0.691210157 | 0.955281419 |
| 0.175910568 | -0.39712916 | 0.691272218 | 0.955281419 |
| 2.686423071 | 0.397126572 | 0.691274126 | 0.955281419 |
| 0.67093051 | 0.397093547 | 0.691298478 | 0.955281419 |
| 0.397677707 | 0.397074011 | 0.691312884 | 0.955281419 |
| 1.600410342 | 0.397066669 | 0.691318298 | 0.955281419 |
| 2.05484301 | -0.397023892 | 0.691349842 | 0.955281419 |

| | | | |
| --- | --- | --- | --- |
| 0.403811922 | 0.397015424 | 0.691356086 | 0.955281419 |
| 1.614638156 | 0.396813911 | 0.691504691 | 0.95531001 |
| 0.618805969 | -0.396778017 | 0.691531163 | 0.95531001 |
| 0.487042219 | -0.396729314 | 0.691567081 | 0.95531001 |
| 0.178387338 | 0.396703936 | 0.691585797 | 0.95531001 |
| 2.071404102 | -0.396628638 | 0.691641331 | 0.95531001 |
| 0.410408346 | -0.396609948 | 0.691655116 | 0.95531001 |
| 1.673088083 | -0.396608147 | 0.691656444 | 0.95531001 |
| 0.981550507 | 0.396606873 | 0.691657383 | 0.95531001 |
| 0.414895343 | -0.39659023 | 0.691669658 | 0.95531001 |
| 1.071039989 | -0.396589841 | 0.691669945 | 0.95531001 |
| 0.578929199 | -0.396558341 | 0.691693178 | 0.95531001 |
| 1.580547757 | 0.3965265 | 0.691716663 | 0.95531001 |
| 2.051740021 | -0.396526253 | 0.691716845 | 0.95531001 |
| 0.786080185 | 0.396493437 | 0.691741048 | 0.95531001 |
| 1.201474384 | -0.396492442 | 0.691741782 | 0.95531001 |
| 0.472775918 | -0.396477615 | 0.691752718 | 0.95531001 |
| 1.164692707 | 0.396358962 | 0.691840236 | 0.955380182 |
| 2.100857252 | 0.396321304 | 0.691868013 | 0.955380182 |
| 0.306939948 | 0.396313154 | 0.691874025 | 0.955380182 |
| 0.6484145 | -0.39625095 | 0.691919908 | 0.955411093 |
| 0.437932931 | 0.396028671 | 0.692083877 | 0.955483724 |
| 0.489275146 | -0.39601284 | 0.692095556 | 0.955483724 |
| 2.668876778 | 0.396003881 | 0.692102165 | 0.955483724 |
| 3.239336665 | 0.395956519 | 0.692137105 | 0.955483724 |
| 0.499810602 | -0.395892673 | 0.692184207 | 0.955483724 |
| 0.469282743 | -0.395806855 | 0.692247519 | 0.955483724 |
| 0.370961999 | -0.395769614 | 0.692274995 | 0.955483724 |
| 0.291923013 | 0.395736879 | 0.692299146 | 0.955483724 |
| 0.325159154 | -0.395732698 | 0.692302231 | 0.955483724 |
| 0.455825659 | -0.395720857 | 0.692310967 | 0.955483724 |
| 0.096545544 | 0.395719404 | 0.692312039 | 0.955483724 |
| 0.365869455 | -0.395685183 | 0.692337287 | 0.955483724 |
| 1.610706527 | 0.39568014 | 0.692341008 | 0.955483724 |
| 1.610706527 | 0.39568014 | 0.692341008 | 0.955483724 |
| 1.557199676 | 0.395618218 | 0.692386695 | 0.955483724 |
| 0.316797562 | -0.395584151 | 0.692411831 | 0.955483724 |
| 2.636115528 | 0.395539873 | 0.692444501 | 0.955483724 |
| 0.140810433 | 0.39551688 | 0.692461466 | 0.955483724 |
| 2.052352209 | -0.39546188 | 0.692502049 | 0.955483724 |
| 1.651901856 | -0.395451882 | 0.692509427 | 0.955483724 |
| 1.757272923 | -0.395450105 | 0.692510737 | 0.955483724 |
| 0.20137177 | -0.395400802 | 0.692547117 | 0.955483724 |
| 1.153269364 | -0.395358902 | 0.692578035 | 0.955483724 |
| 0.518279901 | 0.395268493 | 0.692644749 | 0.955483724 |

| | | | |
|---|---|---|---|
| 0.234691763 | 0.395223302 | 0.692678097 | 0.955483724 |
| 3.230868028 | -0.395186915 | 0.692704949 | 0.955483724 |
| 0.493250496 | -0.395185819 | 0.692705758 | 0.955483724 |
| 0.394433362 | -0.395185215 | 0.692706203 | 0.955483724 |
| 0.333366146 | 0.394881378 | 0.692930434 | 0.955483724 |
| 0.459807893 | -0.394880335 | 0.692931203 | 0.955483724 |
| 0.131715986 | 0.394872055 | 0.692937314 | 0.955483724 |
| 0.173379025 | -0.394868275 | 0.692940105 | 0.955483724 |
| 0.436934502 | 0.394813246 | 0.692980719 | 0.955483724 |
| 0.247108561 | 0.394761056 | 0.693019239 | 0.955483724 |
| 1.689368854 | -0.394750889 | 0.693026742 | 0.955483724 |
| 0.654875871 | 0.394631181 | 0.693115098 | 0.955483724 |
| 0.252581826 | 0.394630623 | 0.69311551 | 0.955483724 |
| 0.992695514 | 0.394618329 | 0.693124584 | 0.955483724 |
| 1.136637247 | -0.394613944 | 0.693127821 | 0.955483724 |
| 0.216659678 | -0.394571809 | 0.693158922 | 0.955483724 |
| 0.71577016 | -0.394514381 | 0.693201312 | 0.955483724 |
| 0.391403939 | -0.394509388 | 0.693204997 | 0.955483724 |
| 0.426055619 | -0.394495565 | 0.693215201 | 0.955483724 |
| 0.201080224 | -0.394413554 | 0.693275738 | 0.955483724 |
| 0.236040354 | -0.394411571 | 0.693277202 | 0.955483724 |
| 1.56522641 | -0.394404569 | 0.693282371 | 0.955483724 |
| 1.24370538 | 0.39428377 | 0.693371544 | 0.955483724 |
| 0.627897533 | 0.39426643 | 0.693384345 | 0.955483724 |
| 0.774609073 | -0.394264271 | 0.693385939 | 0.955483724 |
| 0.852111453 | -0.394250065 | 0.693396426 | 0.955483724 |
| 0.141553595 | 0.394223281 | 0.693416199 | 0.955483724 |
| 0.446845991 | -0.394206169 | 0.693428832 | 0.955483724 |
| 0.366073399 | 0.394169075 | 0.693456216 | 0.955483724 |
| 2.132623525 | -0.394150491 | 0.693469935 | 0.955483724 |
| 0.592105357 | -0.394134091 | 0.693482043 | 0.955483724 |
| 0.138714439 | 0.394120245 | 0.693492265 | 0.955483724 |
| 1.130236805 | 0.394102954 | 0.69350503 | 0.955483724 |
| 0.330552056 | -0.39405538 | 0.693540153 | 0.955483724 |
| 0.324687507 | -0.394012036 | 0.693572153 | 0.955483724 |
| 0.200126927 | 0.393983588 | 0.693593156 | 0.955483724 |
| 0.156978712 | -0.393975836 | 0.69359888 | 0.955483724 |
| 0.599096785 | -0.393941642 | 0.693624125 | 0.955483724 |
| 0.254744008 | 0.39392663 | 0.693635209 | 0.955483724 |
| 1.698756687 | 0.393827948 | 0.693708069 | 0.955483724 |
| 0.059192198 | -0.393810186 | 0.693721183 | 0.955483724 |
| 1.654538343 | -0.393779421 | 0.693743899 | 0.955483724 |
| 2.044059017 | 0.393754419 | 0.69376236 | 0.955483724 |
| 0.441593697 | -0.393744374 | 0.693769776 | 0.955483724 |
| 0.067493961 | 0.393703956 | 0.69379962 | 0.955483724 |

| | | | |
| --- | --- | --- | --- |
| 1.688527307 | -0.393689313 | 0.693810433 | 0.955483724 |
| 0.456457298 | 0.393615774 | 0.693864733 | 0.955483724 |
| 2.759534805 | -0.393610958 | 0.69386829 | 0.955483724 |
| 0.691563024 | 0.393484565 | 0.693961622 | 0.955483724 |
| 1.179183022 | 0.393454401 | 0.693983896 | 0.955483724 |
| 0.121566194 | 0.393437405 | 0.693996447 | 0.955483724 |
| 0.436862481 | -0.39343032 | 0.694001679 | 0.955483724 |
| 1.00555133 | -0.393430122 | 0.694001826 | 0.955483724 |
| 0.373108182 | -0.393414261 | 0.694013538 | 0.955483724 |
| 1.596844773 | -0.393395116 | 0.694027677 | 0.955483724 |
| 2.097317674 | 0.39336432 | 0.694050418 | 0.955483724 |
| 0.163092858 | 0.393336552 | 0.694070925 | 0.955483724 |
| 2.700000498 | -0.3932959 | 0.694100946 | 0.955483724 |
| 0.271048593 | -0.393245047 | 0.694138502 | 0.955483724 |
| 2.68537841 | 0.393212557 | 0.694162496 | 0.955483724 |
| 0.321366922 | 0.39318473 | 0.694183047 | 0.955483724 |
| 0.266383467 | -0.393178906 | 0.694187348 | 0.955483724 |
| 0.530435174 | 0.393176507 | 0.69418912 | 0.955483724 |
| 0.601040038 | -0.393123687 | 0.69422813 | 0.955483724 |
| 2.659452533 | 0.393108902 | 0.69423905 | 0.955483724 |
| 1.111859399 | -0.393102114 | 0.694244063 | 0.955483724 |
| 2.649117595 | -0.393093078 | 0.694250737 | 0.955483724 |
| 1.633038757 | 0.393070302 | 0.694267558 | 0.955483724 |
| 0.555050061 | 0.393010236 | 0.694311921 | 0.955483724 |
| 0.096358263 | -0.39290629 | 0.694388696 | 0.955483724 |
| 2.142797908 | 0.392876261 | 0.694410875 | 0.955483724 |
| 0.359221888 | 0.39285421 | 0.694427163 | 0.955483724 |
| 3.237973883 | 0.392793903 | 0.694471709 | 0.955483724 |
| 1.565571252 | 0.392776574 | 0.694484508 | 0.955483724 |
| 1.272063355 | -0.392762694 | 0.694494761 | 0.955483724 |
| 0.314356395 | -0.392743279 | 0.694509102 | 0.955483724 |
| 2.145585758 | 0.392738757 | 0.694512442 | 0.955483724 |
| 0.653538119 | 0.392738059 | 0.694512958 | 0.955483724 |
| 3.23409999 | 0.392732311 | 0.694517203 | 0.955483724 |
| 0.904070282 | -0.392719447 | 0.694526705 | 0.955483724 |
| 2.657563894 | -0.392689389 | 0.694548909 | 0.955483724 |
| 0.356786543 | -0.392660667 | 0.694570125 | 0.955483724 |
| 0.53650465 | -0.392648911 | 0.694578809 | 0.955483724 |
| 1.75938227 | 0.392593196 | 0.694619966 | 0.955483724 |
| 2.670262393 | 0.392546927 | 0.694654145 | 0.955483724 |
| 1.019407681 | 0.392525709 | 0.69466982 | 0.955483724 |
| 0.510588426 | 0.39250231 | 0.694687105 | 0.955483724 |
| 1.144090282 | -0.392484496 | 0.694700265 | 0.955483724 |
| 0.4422577 | 0.392482964 | 0.694701397 | 0.955483724 |
| 1.681472928 | -0.392471648 | 0.694709756 | 0.955483724 |

| | | | |
|---|---|---|---|
| 0.706572499 | -0.392460445 | 0.694718032 | 0.955483724 |
| 0.194815474 | 0.392452078 | 0.694724213 | 0.955483724 |
| 2.100712384 | 0.392421555 | 0.694746762 | 0.955483724 |
| 0.226016621 | -0.392388845 | 0.694770927 | 0.955483724 |
| 0.179758289 | 0.392350006 | 0.69479962 | 0.955483724 |
| 0.566501584 | 0.392274473 | 0.694855423 | 0.955483724 |
| 2.122892462 | -0.392268034 | 0.69486018 | 0.955483724 |
| 0.736001254 | -0.392235068 | 0.694884536 | 0.955483724 |
| 2.026939878 | -0.392231785 | 0.694886961 | 0.955483724 |
| 0.998225361 | 0.392164674 | 0.694936544 | 0.955483724 |
| 1.144662232 | 0.392145397 | 0.694950787 | 0.955483724 |
| 1.084322573 | -0.39209454 | 0.694988361 | 0.955483724 |
| 2.870144978 | 0.392007632 | 0.695052575 | 0.955483724 |
| 0.350546368 | -0.391996134 | 0.69506107 | 0.955483724 |
| 2.138404224 | -0.39198918 | 0.695066209 | 0.955483724 |
| 0.162567903 | -0.391983301 | 0.695070552 | 0.955483724 |
| 1.183985842 | -0.39194608 | 0.695098055 | 0.955483724 |
| 0.452841626 | -0.39192799 | 0.695111421 | 0.955483724 |
| 0.481709831 | -0.391911053 | 0.695123936 | 0.955483724 |
| 0.104859747 | -0.391886387 | 0.695142162 | 0.955483724 |
| 0.247553371 | -0.391849314 | 0.695169555 | 0.955483724 |
| 0.438954759 | 0.391796859 | 0.695208316 | 0.955483724 |
| 0.252319135 | -0.39176707 | 0.695230328 | 0.955483724 |
| 2.152532831 | 0.391747132 | 0.695245062 | 0.955483724 |
| 2.146687343 | 0.391659921 | 0.695309507 | 0.955483724 |
| 0.093083238 | 0.391631243 | 0.6953307 | 0.955483724 |
| 2.079961413 | 0.391630665 | 0.695331127 | 0.955483724 |
| 1.176043743 | -0.391628711 | 0.695332571 | 0.955483724 |
| 1.377244922 | 0.39162802 | 0.695333082 | 0.955483724 |
| 0.334669161 | 0.391559562 | 0.695383672 | 0.955518346 |
| 2.064374435 | 0.391530322 | 0.69540528 | 0.955518346 |
| 0.297083252 | -0.391348 | 0.695540023 | 0.955671192 |
| 2.107460346 | -0.391226637 | 0.695629721 | 0.955761481 |
| 1.149318964 | -0.391177334 | 0.695666161 | 0.955761481 |
| 0.198237246 | -0.391163674 | 0.695676258 | 0.955761481 |
| 0.474410028 | -0.391107914 | 0.695717471 | 0.955785806 |
| 0.362040012 | -0.391000036 | 0.695797209 | 0.955863054 |
| 0.407322348 | -0.390906947 | 0.695866019 | 0.955917411 |
| 2.697939423 | 0.390854796 | 0.695904569 | 0.955917411 |
| 1.217628857 | -0.390851087 | 0.695907311 | 0.955917411 |
| 1.139464271 | 0.390786394 | 0.695955133 | 0.955926024 |
| 0.339893717 | 0.390778993 | 0.695960604 | 0.955926024 |
| 0.453276355 | -0.390720125 | 0.696004121 | 0.955953502 |
| 0.083765698 | -0.390634929 | 0.696067103 | 0.956007711 |
| 0.663818969 | 0.390518635 | 0.696153078 | 0.956079565 |

| | | | |
|---|---|---|---|
| 0.268580075 | -0.390500549 | 0.69616645 | 0.956079565 |
| 0.11900166 | 0.390444282 | 0.696208048 | 0.956092975 |
| 0.238634627 | -0.390423727 | 0.696223245 | 0.956092975 |
| 0.732277065 | -0.3903029 | 0.696312579 | 0.956150845 |
| 1.620538986 | 0.390246772 | 0.696354079 | 0.956150845 |
| 0.636108885 | 0.390241046 | 0.696358313 | 0.956150845 |
| 0.488350283 | 0.39016388 | 0.696415369 | 0.956150845 |
| 3.231595485 | -0.390162767 | 0.696416192 | 0.956150845 |
| 3.23182561 | -0.390162285 | 0.696416548 | 0.956150845 |
| 0.535661751 | -0.390144087 | 0.696430004 | 0.956150845 |
| 0.429263539 | -0.390025175 | 0.696517931 | 0.956170812 |
| 0.500946347 | 0.389891281 | 0.696616941 | 0.956170812 |
| 0.335847416 | -0.389882382 | 0.696623522 | 0.956170812 |
| 0.090106239 | 0.389833166 | 0.696659917 | 0.956170812 |
| 0.491752871 | 0.389824681 | 0.696666192 | 0.956170812 |
| 3.228382512 | 0.389795508 | 0.696687765 | 0.956170812 |
| 1.583912509 | 0.389714083 | 0.696747981 | 0.956170812 |
| 0.190033203 | -0.389696483 | 0.696760998 | 0.956170812 |
| 0.450578133 | 0.389671662 | 0.696779354 | 0.956170812 |
| 1.628549218 | 0.389579786 | 0.696847302 | 0.956170812 |
| 0.554536955 | -0.389524606 | 0.696888112 | 0.956170812 |
| 0.529752909 | 0.389516975 | 0.696893756 | 0.956170812 |
| 1.635212063 | 0.389480273 | 0.696920901 | 0.956170812 |
| 1.661022426 | -0.389462762 | 0.696933852 | 0.956170812 |
| 2.018863592 | 0.389306253 | 0.697049611 | 0.956170812 |
| 1.642222119 | 0.389293218 | 0.697059253 | 0.956170812 |
| 1.60189895 | -0.389292287 | 0.697059941 | 0.956170812 |
| 0.562808066 | 0.389287883 | 0.697063199 | 0.956170812 |
| 0.427180816 | -0.389286032 | 0.697064568 | 0.956170812 |
| 2.683838562 | 0.389273213 | 0.697074049 | 0.956170812 |
| 0.372013208 | -0.389267234 | 0.697078472 | 0.956170812 |
| 2.647132741 | -0.389211748 | 0.697119513 | 0.956170812 |
| 0.323490136 | -0.389210069 | 0.697120755 | 0.956170812 |
| 2.171472078 | -0.389209398 | 0.697121252 | 0.956170812 |
| 3.236950771 | 0.389198081 | 0.697129623 | 0.956170812 |
| 0.090726568 | -0.389173549 | 0.697147769 | 0.956170812 |
| 1.226010813 | 0.38914595 | 0.697168184 | 0.956170812 |
| 1.565323641 | 0.389144091 | 0.697169559 | 0.956170812 |
| 0.169888083 | 0.389131326 | 0.697179001 | 0.956170812 |
| 0.205457062 | 0.38910115 | 0.697201323 | 0.956170812 |
| 0.136465909 | 0.389095519 | 0.697205488 | 0.956170812 |
| 0.163579986 | -0.389072455 | 0.697222549 | 0.956170812 |
| 0.784931727 | -0.389022303 | 0.697259648 | 0.956170812 |
| 1.067333555 | -0.388948807 | 0.697314016 | 0.956170812 |
| 2.707966297 | -0.388947992 | 0.697314619 | 0.956170812 |

| | | | |
|---|---|---|---|
| 2.707966297 | -0.388947992 | 0.697314619 | 0.956170812 |
| 0.46932145 | -0.388947894 | 0.697314692 | 0.956170812 |
| 1.57158526 | -0.388852161 | 0.697385512 | 0.956229052 |
| 0.744058134 | -0.388826897 | 0.697404203 | 0.956229052 |
| 2.739207408 | -0.388772179 | 0.697444683 | 0.956250266 |
| 0.485057531 | -0.38870013 | 0.697497986 | 0.956250266 |
| 0.275610474 | -0.38861833 | 0.697558505 | 0.956250266 |
| 2.67702644 | 0.388606025 | 0.697567609 | 0.956250266 |
| 1.62399673 | -0.38859173 | 0.697578185 | 0.956250266 |
| 0.752289538 | 0.388578901 | 0.697587677 | 0.956250266 |
| 0.83294221 | -0.388556009 | 0.697604614 | 0.956250266 |
| 1.100841747 | -0.388551663 | 0.697607829 | 0.956250266 |
| 0.568380474 | -0.388413266 | 0.697710229 | 0.956358387 |
| 2.031125143 | -0.388349218 | 0.697757619 | 0.956379908 |
| 1.14434716 | -0.388327898 | 0.697773394 | 0.956379908 |
| 0.17166748 | 0.388296676 | 0.697796497 | 0.956379908 |
| 0.182290865 | 0.388253727 | 0.697828277 | 0.956391225 |
| 0.274502341 | 0.388162364 | 0.697895883 | 0.956413288 |
| 1.52609897 | 0.388090334 | 0.697949185 | 0.956413288 |
| 0.24477822 | 0.388084129 | 0.697953777 | 0.956413288 |
| 1.043016908 | -0.388059536 | 0.697971976 | 0.956413288 |
| 0.404296911 | 0.388040182 | 0.697986298 | 0.956413288 |
| 0.165740657 | -0.388037766 | 0.697988086 | 0.956413288 |
| 0.473954536 | 0.387968238 | 0.698039539 | 0.956413288 |
| 0.409565284 | -0.38792844 | 0.698068991 | 0.956413288 |
| 2.675557844 | 0.387882289 | 0.698103145 | 0.956413288 |
| 0.510465965 | -0.387874342 | 0.698109027 | 0.956413288 |
| 0.097078506 | -0.38786497 | 0.698115963 | 0.956413288 |
| 0.531390704 | 0.387850521 | 0.698126656 | 0.956413288 |
| 1.021228116 | 0.387764256 | 0.698190499 | 0.956465794 |
| 0.112315804 | 0.387702941 | 0.698235879 | 0.956465794 |
| 0.378621586 | -0.387615382 | 0.698300684 | 0.956465794 |
| 1.687635762 | 0.387614317 | 0.698301472 | 0.956465794 |
| 1.201423538 | 0.387593621 | 0.69831679 | 0.956465794 |
| 0.561018194 | -0.38755955 | 0.698342008 | 0.956465794 |
| 0.955091199 | -0.387524678 | 0.698367819 | 0.956465794 |
| 2.065063398 | 0.387523098 | 0.698368989 | 0.956465794 |
| 0.136010088 | 0.387512674 | 0.698376704 | 0.956465794 |
| 0.454913035 | -0.387395993 | 0.69846307 | 0.956526438 |
| 0.714131277 | 0.387381285 | 0.698473956 | 0.956526438 |
| 0.11448991 | 0.3873575 | 0.698491563 | 0.956526438 |
| 1.579599037 | -0.38730261 | 0.698532193 | 0.956549861 |
| 1.607001534 | -0.387263809 | 0.698560916 | 0.956556975 |
| 2.655484257 | 0.38714747 | 0.698647037 | 0.956601945 |
| 0.683403706 | 0.387083182 | 0.698694628 | 0.956601945 |

| | | | |
| --- | --- | --- | --- |
| 0.308820604 | -0.387064342 | 0.698708575 | 0.956601945 |
| 0.465695788 | 0.387052835 | 0.698717094 | 0.956601945 |
| 0.458710483 | -0.387024304 | 0.698738215 | 0.956601945 |
| 2.162687181 | 0.38697367 | 0.6987757 | 0.956601945 |
| 2.10329549 | -0.386942257 | 0.698798957 | 0.956601945 |
| 0.19382776 | 0.386938776 | 0.698801534 | 0.956601945 |
| 3.227913636 | -0.386896687 | 0.698832694 | 0.956601945 |
| 0.103668885 | -0.386882558 | 0.698843155 | 0.956601945 |
| 0.499982319 | -0.386869848 | 0.698852564 | 0.956601945 |
| 2.657326405 | 0.386747771 | 0.698942947 | 0.956679038 |
| 2.047597705 | 0.386698916 | 0.698979119 | 0.956679038 |
| 0.620039085 | 0.386686674 | 0.698988183 | 0.956679038 |
| 2.185694032 | 0.386514566 | 0.699115617 | 0.956679038 |
| 0.093322556 | 0.386490069 | 0.699133756 | 0.956679038 |
| 0.304699195 | -0.386486304 | 0.699136544 | 0.956679038 |
| 1.17019331 | -0.386481706 | 0.699139948 | 0.956679038 |
| 1.236655233 | 0.386380488 | 0.699214899 | 0.956679038 |
| 0.223107641 | -0.386321898 | 0.699258285 | 0.956679038 |
| 0.349110388 | 0.3863028 | 0.699272427 | 0.956679038 |
| 2.067702659 | 0.386293168 | 0.69927956 | 0.956679038 |
| 1.729575032 | 0.386257255 | 0.699306154 | 0.956679038 |
| 0.106229926 | -0.38625026 | 0.699311334 | 0.956679038 |
| 0.553374874 | 0.386137372 | 0.699394933 | 0.956679038 |
| 1.081426105 | 0.386089152 | 0.699430644 | 0.956679038 |
| 0.233415267 | 0.386084887 | 0.699433802 | 0.956679038 |
| 0.841267332 | 0.386082279 | 0.699435734 | 0.956679038 |
| 0.291169146 | 0.386070207 | 0.699444674 | 0.956679038 |
| 0.458032673 | 0.386040557 | 0.699466632 | 0.956679038 |
| 0.385258558 | 0.386033277 | 0.699472024 | 0.956679038 |
| 0.385258558 | 0.386033277 | 0.699472024 | 0.956679038 |
| 0.385258558 | 0.386033277 | 0.699472024 | 0.956679038 |
| 0.385258558 | 0.386033277 | 0.699472024 | 0.956679038 |
| 2.684601027 | -0.386031145 | 0.699473603 | 0.956679038 |
| 3.23880007 | 0.385987955 | 0.699505589 | 0.956690603 |
| 0.396016105 | -0.385942373 | 0.699539348 | 0.956694039 |
| 0.158638353 | 0.385892095 | 0.699576586 | 0.956694039 |
| 0.248264114 | -0.385866473 | 0.699595562 | 0.956694039 |
| 0.193940314 | -0.385819776 | 0.699630148 | 0.956694039 |
| 0.275777847 | -0.385810304 | 0.699637163 | 0.956694039 |
| 0.352035139 | -0.38579394 | 0.699649283 | 0.956694039 |
| 0.538282149 | -0.385735259 | 0.699692747 | 0.95671621 |
| 0.260209159 | -0.385685649 | 0.699729493 | 0.95671621 |
| 0.725644264 | -0.385676743 | 0.699736089 | 0.95671621 |
| 0.453654891 | -0.38564051 | 0.699762927 | 0.956720731 |
| 0.732508788 | -0.385557675 | 0.699824284 | 0.956731804 |

| | | | |
|---|---|---|---|
| 0.472434826 | 0.385553361 | 0.69982748 | 0.956731804 |
| 0.615624807 | -0.385468979 | 0.699889986 | 0.956731804 |
| 0.162735705 | 0.385420671 | 0.69992577 | 0.956731804 |
| 0.221269588 | 0.385331255 | 0.699992008 | 0.956731804 |
| 2.165878269 | -0.385329838 | 0.699993058 | 0.956731804 |
| 0.649299042 | -0.385314369 | 0.700004517 | 0.956731804 |
| 1.172536894 | -0.385282045 | 0.700028463 | 0.956731804 |
| 0.22277742 | -0.385246682 | 0.70005466 | 0.956731804 |
| 0.368492765 | -0.385242631 | 0.700057661 | 0.956731804 |
| 2.112726709 | 0.385211639 | 0.700080621 | 0.956731804 |
| 0.408714328 | -0.385182865 | 0.700101938 | 0.956731804 |
| 0.391636915 | -0.385164735 | 0.700115369 | 0.956731804 |
| 0.535699088 | -0.385150663 | 0.700125794 | 0.956731804 |
| 1.5756288 | 0.385120683 | 0.700148005 | 0.956731804 |
| 2.677844838 | -0.385015796 | 0.700225713 | 0.956731804 |
| 1.083114768 | 0.384996975 | 0.700239656 | 0.956731804 |
| 0.359069412 | -0.384990477 | 0.700244471 | 0.956731804 |
| 0.293020823 | -0.384989463 | 0.700245222 | 0.956731804 |
| 0.527371449 | 0.384915553 | 0.700299982 | 0.956731804 |
| 0.64496585 | -0.38490051 | 0.700311128 | 0.956731804 |
| 0.763270209 | 0.384877918 | 0.700327867 | 0.956731804 |
| 1.552815688 | -0.384869692 | 0.700333961 | 0.956731804 |
| 2.701301653 | -0.384867244 | 0.700335775 | 0.956731804 |
| 0.779292874 | -0.384757053 | 0.700417421 | 0.956763826 |
| 1.097215495 | -0.38474033 | 0.700429812 | 0.956763826 |
| 1.097215495 | -0.38474033 | 0.700429812 | 0.956763826 |
| 1.009147206 | -0.384674458 | 0.700478622 | 0.956796604 |
| 0.125724698 | -0.384630217 | 0.700511404 | 0.956796604 |
| 1.659220673 | 0.384612669 | 0.700524407 | 0.956796604 |
| 0.406101399 | 0.384572758 | 0.70055398 | 0.956804855 |
| 0.290107739 | -0.38449429 | 0.700612127 | 0.956852128 |
| 0.315567707 | -0.384445874 | 0.700648005 | 0.956868986 |
| 1.192459377 | -0.384371209 | 0.700703336 | 0.956905577 |
| 0.486778468 | 0.384346202 | 0.700721868 | 0.956905577 |
| 0.306761465 | -0.384312441 | 0.700746888 | 0.956907604 |
| 1.050981049 | -0.384272328 | 0.700776615 | 0.956916058 |
| 0.222718715 | 0.384109725 | 0.700897124 | 0.957006094 |
| 0.270357213 | 0.384053206 | 0.700939013 | 0.957006094 |
| 0.153487082 | -0.384044281 | 0.700945628 | 0.957006094 |
| 0.075963165 | -0.384027112 | 0.700958353 | 0.957006094 |
| 0.865522362 | 0.384012036 | 0.700969527 | 0.957006094 |
| 0.215618268 | -0.383991024 | 0.7009851 | 0.957006094 |
| 3.235311527 | 0.383961049 | 0.701007317 | 0.957006094 |
| 2.173722396 | 0.383781433 | 0.70114045 | 0.95714834 |
| 0.60097714 | -0.383756954 | 0.701158595 | 0.95714834 |

| | | | |
|---|---|---|---|
| 1.26515831 | 0.383697077 | 0.701202979 | 0.957154312 |
| 0.233117029 | 0.383665615 | 0.701226301 | 0.957154312 |
| 1.548832353 | 0.383655775 | 0.701233595 | 0.957154312 |
| 2.086274356 | -0.383621746 | 0.70125882 | 0.95715661 |
| 3.230082155 | -0.38357955 | 0.7012901 | 0.957167172 |
| 1.583911072 | 0.38352388 | 0.701331368 | 0.957191365 |
| 0.582620865 | -0.383376253 | 0.701440808 | 0.957276538 |
| 1.64448665 | -0.383376179 | 0.701440863 | 0.957276538 |
| 0.186395042 | 0.383333536 | 0.701472477 | 0.957287549 |
| 0.302726633 | 0.383241301 | 0.701540857 | 0.957321592 |
| 0.171780134 | -0.383162507 | 0.701599276 | 0.957321592 |
| 0.236351044 | 0.383089482 | 0.701653418 | 0.957321592 |
| 0.10930672 | 0.383042907 | 0.701687951 | 0.957321592 |
| 0.370133751 | 0.383037854 | 0.701691697 | 0.957321592 |
| 3.228263146 | 0.383028271 | 0.701698802 | 0.957321592 |
| 0.259292748 | -0.38299023 | 0.701727008 | 0.957321592 |
| 0.646958722 | -0.38293449 | 0.701768338 | 0.957321592 |
| 2.060403357 | 0.382933101 | 0.701769367 | 0.957321592 |
| 0.43491449 | 0.382917468 | 0.701780959 | 0.957321592 |
| 3.22956879 | 0.382905912 | 0.701789528 | 0.957321592 |
| 2.687794231 | 0.38286317 | 0.701821221 | 0.957321592 |
| 0.140190273 | -0.382795296 | 0.701871549 | 0.957321592 |
| 0.673709344 | 0.382781574 | 0.701881724 | 0.957321592 |
| 0.307445687 | 0.382774511 | 0.701886962 | 0.957321592 |
| 1.264529516 | 0.382745448 | 0.701908513 | 0.957321592 |
| 0.39737687 | 0.382733197 | 0.701917597 | 0.957321592 |
| 0.174511579 | 0.382728278 | 0.701921245 | 0.957321592 |
| 3.23636236 | 0.382656155 | 0.701974728 | 0.957349249 |
| 0.387131459 | 0.382579672 | 0.702031445 | 0.957349249 |
| 0.33894451 | 0.382575342 | 0.702034656 | 0.957349249 |
| 2.650113419 | 0.382544184 | 0.702057763 | 0.957349249 |
| 0.321267807 | 0.382539869 | 0.702060962 | 0.957349249 |
| 0.427766494 | 0.382448217 | 0.702128931 | 0.957349249 |
| 2.024885865 | 0.382438049 | 0.702136472 | 0.957349249 |
| 2.102943486 | -0.382436708 | 0.702137467 | 0.957349249 |
| 0.105749241 | -0.382415169 | 0.702153441 | 0.957349249 |
| 0.1715552 | 0.382289452 | 0.702246678 | 0.957444265 |
| 0.34581095 | 0.382188721 | 0.702321388 | 0.957471458 |
| 1.260516164 | 0.382176277 | 0.702330617 | 0.957471458 |
| 0.149210091 | -0.382155489 | 0.702346035 | 0.957471458 |
| 1.278263736 | -0.382135191 | 0.70236109 | 0.957471458 |
| 3.232588318 | 0.382103805 | 0.702384369 | 0.957471458 |
| 2.651686952 | 0.3820194 | 0.702446975 | 0.957516478 |
| 0.713142206 | 0.381941423 | 0.702504814 | 0.957516478 |
| 0.226065041 | 0.381905695 | 0.702531316 | 0.957516478 |

| | | | |
|---|---|---|---|
| 3.231923213 | 0.381893218 | 0.702540571 | 0.957516478 |
| 0.403503626 | -0.381882349 | 0.702548633 | 0.957516478 |
| 0.401830608 | 0.38186878 | 0.702558699 | 0.957516478 |
| 3.231052674 | -0.381828523 | 0.702588561 | 0.957518545 |
| 0.369660768 | 0.381792933 | 0.702614961 | 0.957518545 |
| 0.212211117 | -0.381752432 | 0.702645005 | 0.957518545 |
| 0.256550202 | 0.381715351 | 0.702672512 | 0.957518545 |
| 2.05832863 | -0.381707997 | 0.702677968 | 0.957518545 |
| 1.008541165 | -0.381661013 | 0.702712822 | 0.957524208 |
| 3.232808633 | 0.381638901 | 0.702729225 | 0.957524208 |
| 2.182219976 | 0.381578503 | 0.702774032 | 0.957537923 |
| 0.376382965 | -0.381561841 | 0.702786393 | 0.957537923 |
| 1.209320755 | -0.381425679 | 0.702887409 | 0.957553526 |
| 1.627454794 | -0.381410613 | 0.702898587 | 0.957553526 |
| 2.647607777 | -0.381367206 | 0.702930792 | 0.957553526 |
| 1.083569056 | -0.381346984 | 0.702945794 | 0.957553526 |
| 0.737033544 | 0.381318973 | 0.702966577 | 0.957553526 |
| 1.712971128 | -0.381314424 | 0.702969952 | 0.957553526 |
| 2.08947225 | 0.381295208 | 0.702984209 | 0.957553526 |
| 3.228290122 | 0.381285345 | 0.702991527 | 0.957553526 |
| 0.632477346 | -0.381210747 | 0.703046875 | 0.957553526 |
| 2.732867357 | -0.381195553 | 0.703058148 | 0.957553526 |
| 0.432720971 | 0.38118673 | 0.703064695 | 0.957553526 |
| 0.152652151 | 0.381158561 | 0.703085596 | 0.957553526 |
| 0.223452363 | -0.381133422 | 0.703104249 | 0.957553526 |
| 0.543452477 | -0.381067134 | 0.703153434 | 0.957553526 |
| 1.514308262 | 0.381017942 | 0.703189935 | 0.957553526 |
| 0.139182472 | -0.381013046 | 0.703193568 | 0.957553526 |
| 0.219488495 | 0.381006779 | 0.703198219 | 0.957553526 |
| 0.444670956 | 0.380904616 | 0.703274027 | 0.957624683 |
| 0.56277223 | 0.380871845 | 0.703298345 | 0.957625724 |
| 0.416038282 | 0.380744829 | 0.703392601 | 0.957708993 |
| 0.230270844 | 0.380696563 | 0.70342842 | 0.957708993 |
| 3.235689713 | -0.380671028 | 0.70344737 | 0.957708993 |
| 1.223672666 | -0.380639026 | 0.703471119 | 0.957708993 |
| 1.151106839 | 0.380630729 | 0.703477276 | 0.957708993 |
| 0.11219861 | 0.380552105 | 0.703535627 | 0.957745376 |
| 1.594780116 | -0.380493794 | 0.703578903 | 0.957745376 |
| 1.574248022 | 0.380474725 | 0.703593055 | 0.957745376 |
| 1.256995869 | 0.3804134 | 0.70363857 | 0.957745376 |
| 1.239568071 | 0.380401386 | 0.703647486 | 0.957745376 |
| 0.070604248 | -0.380345726 | 0.703688797 | 0.957745376 |
| 1.501555245 | -0.38027733 | 0.703739562 | 0.957745376 |
| 1.501555245 | -0.38027733 | 0.703739562 | 0.957745376 |
| 1.501555245 | -0.38027733 | 0.703739562 | 0.957745376 |

| | | | |
|---|---|---|---|
| 1.501555245 | -0.38027733 | 0.703739562 | 0.957745376 |
| 2.656914415 | 0.380233617 | 0.703772007 | 0.957752104 |
| 1.504966459 | 0.380207196 | 0.703791618 | 0.957752104 |
| 0.41400783 | -0.380123762 | 0.703853547 | 0.957804322 |
| 0.080742414 | -0.38000289 | 0.70394327 | 0.957887222 |
| 0.577283469 | -0.379967814 | 0.703969307 | 0.957887222 |
| 2.114391613 | 0.379946477 | 0.703985146 | 0.957887222 |
| 0.101598696 | 0.37975788 | 0.704125151 | 0.958045659 |
| 0.123079247 | -0.379629078 | 0.704220773 | 0.958052293 |
| 0.202167242 | 0.379623387 | 0.704224998 | 0.958052293 |
| 3.236486 | 0.379596317 | 0.704245095 | 0.958052293 |
| 1.063498001 | 0.379575762 | 0.704260356 | 0.958052293 |
| 2.645621263 | 0.379516022 | 0.704304709 | 0.958052293 |
| 0.592567888 | 0.379512793 | 0.704307106 | 0.958052293 |
| 1.099265511 | -0.37937589 | 0.704408752 | 0.958052293 |
| 0.720597623 | -0.379361344 | 0.704419552 | 0.958052293 |
| 3.237634858 | 0.379292731 | 0.704470497 | 0.958052293 |
| 3.239532435 | 0.379227562 | 0.704518886 | 0.958052293 |
| 0.370473366 | -0.37921994 | 0.704524546 | 0.958052293 |
| 0.510795079 | 0.379204471 | 0.704536032 | 0.958052293 |
| 1.27211536 | 0.379157645 | 0.704570801 | 0.958052293 |
| 1.226285469 | 0.379145755 | 0.704579631 | 0.958052293 |
| 0.279173938 | 0.379133723 | 0.704588565 | 0.958052293 |
| 2.081321969 | -0.379105795 | 0.704609303 | 0.958052293 |
| 0.260097074 | 0.379093636 | 0.704618332 | 0.958052293 |
| 2.687968265 | -0.379089022 | 0.704621758 | 0.958052293 |
| 3.230473583 | 0.379054174 | 0.704647635 | 0.958052293 |
| 0.41282876 | 0.379046778 | 0.704653127 | 0.958052293 |
| 2.642030718 | -0.379046234 | 0.704653531 | 0.958052293 |
| 2.083316163 | 0.379031378 | 0.704664563 | 0.958052293 |
| 0.910519651 | 0.379021374 | 0.704671991 | 0.958052293 |
| 3.230369607 | -0.378873272 | 0.704781973 | 0.958159401 |
| 0.122552697 | -0.378851819 | 0.704797904 | 0.958159401 |
| 2.788160385 | 0.378767598 | 0.704860451 | 0.9581648 |
| 0.520804766 | 0.37872301 | 0.704893564 | 0.9581648 |
| 0.172161441 | 0.378722145 | 0.704894207 | 0.9581648 |
| 2.677892444 | 0.378676044 | 0.704928445 | 0.9581648 |
| 0.082240429 | -0.378650299 | 0.704947566 | 0.9581648 |
| 0.684822395 | 0.378645809 | 0.7049509 | 0.9581648 |
| 1.647521377 | 0.378624345 | 0.704966841 | 0.9581648 |
| 0.416952191 | 0.378566684 | 0.705009666 | 0.958173428 |
| 2.73507695 | 0.378550628 | 0.705021591 | 0.958173428 |
| 1.037205889 | 0.378520606 | 0.705043889 | 0.958173428 |
| 0.571898957 | -0.378463672 | 0.705086176 | 0.958196806 |
| 2.057113254 | 0.378433985 | 0.705108226 | 0.958196806 |

| | | | |
|---|---|---|---|
| 1.098480818 | 0.378326416 | 0.705188124 | 0.958255702 |
| 3.23411157 | 0.378282714 | 0.705220585 | 0.958255702 |
| 0.10723223 | -0.378234885 | 0.705256113 | 0.958255702 |
| 0.212288958 | 0.378225859 | 0.705262817 | 0.958255702 |
| 0.632653943 | 0.378200303 | 0.7052818 | 0.958255702 |
| 0.24986352 | 0.378167776 | 0.705305962 | 0.958255702 |
| 0.271899582 | 0.378133642 | 0.705331318 | 0.958255702 |
| 2.049342113 | 0.3781218 | 0.705340115 | 0.958255702 |
| 3.233181633 | 0.377879073 | 0.705520429 | 0.9583654 |
| 0.590628188 | 0.377868751 | 0.705528098 | 0.9583654 |
| 0.521325704 | 0.377859641 | 0.705534866 | 0.9583654 |
| 0.574109906 | 0.377842337 | 0.705547721 | 0.9583654 |
| 0.480195543 | 0.377838225 | 0.705550775 | 0.9583654 |
| 0.176090273 | -0.377822729 | 0.705562288 | 0.9583654 |
| 0.146085049 | 0.377749957 | 0.705616352 | 0.958380128 |
| 1.184096196 | 0.377683607 | 0.705665647 | 0.958380128 |
| 3.234288031 | 0.377621484 | 0.705711803 | 0.958380128 |
| 1.197299879 | -0.377614962 | 0.705716648 | 0.958380128 |
| 3.238554105 | 0.37759134 | 0.705734199 | 0.958380128 |
| 2.065438913 | 0.377545553 | 0.705768218 | 0.958380128 |
| 2.065438913 | 0.377545553 | 0.705768218 | 0.958380128 |
| 0.213844908 | -0.377531017 | 0.705779019 | 0.958380128 |
| 0.102851245 | 0.377522594 | 0.705785277 | 0.958380128 |
| 0.489600092 | 0.377474268 | 0.705821184 | 0.958386378 |
| 1.586737452 | -0.37745295 | 0.705837023 | 0.958386378 |
| 0.523278244 | 0.377345723 | 0.705916697 | 0.958386852 |
| 0.466129713 | 0.377322884 | 0.705933668 | 0.958386852 |
| 2.713552083 | 0.377298497 | 0.705951789 | 0.958386852 |
| 2.176268126 | -0.377222555 | 0.70600822 | 0.958386852 |
| 0.763371767 | -0.37718607 | 0.706035332 | 0.958386852 |
| 0.528283498 | 0.377143565 | 0.706066917 | 0.958386852 |
| 0.39841748 | -0.377141223 | 0.706068657 | 0.958386852 |
| 0.54965913 | 0.377088271 | 0.706108007 | 0.958386852 |
| 1.191955415 | -0.376961298 | 0.706202366 | 0.958386852 |
| 2.720500586 | -0.376948519 | 0.706211864 | 0.958386852 |
| 0.304408401 | -0.376933022 | 0.706223381 | 0.958386852 |
| 2.690690275 | 0.376914608 | 0.706237065 | 0.958386852 |
| 0.222704922 | 0.376836413 | 0.706295179 | 0.958386852 |
| 2.134580662 | -0.376822386 | 0.706305604 | 0.958386852 |
| 1.057505683 | 0.376783056 | 0.706334834 | 0.958386852 |
| 3.235891838 | -0.376765183 | 0.706348117 | 0.958386852 |
| 1.574021932 | -0.37672382 | 0.706378859 | 0.958386852 |
| 3.23665055 | 0.376718798 | 0.706382592 | 0.958386852 |
| 2.097802318 | -0.376704386 | 0.706393303 | 0.958386852 |
| 2.117369615 | -0.376658164 | 0.706427657 | 0.958386852 |

| | | | |
|---|---|---|---|
| 2.117369615 | -0.376658164 | 0.706427657 | 0.958386852 |
| 2.117369615 | -0.376658164 | 0.706427657 | 0.958386852 |
| 0.401695852 | 0.376635256 | 0.706444684 | 0.958386852 |
| 1.59477205 | 0.376625961 | 0.706451592 | 0.958386852 |
| 1.53935726 | -0.376621834 | 0.70645466 | 0.958386852 |
| 1.380398723 | 0.376617203 | 0.706458102 | 0.958386852 |
| 0.447874581 | -0.376558528 | 0.706501712 | 0.958386852 |
| 1.655565871 | -0.37652763 | 0.706524679 | 0.958386852 |
| 0.888010951 | -0.376507107 | 0.706539933 | 0.958386852 |
| 0.375006856 | 0.376500922 | 0.70654453 | 0.958386852 |
| 0.506435259 | 0.376448877 | 0.706583215 | 0.958407352 |
| 2.704158831 | 0.376389792 | 0.706627134 | 0.958434948 |
| 3.238879263 | 0.376278134 | 0.706710133 | 0.958469206 |
| 2.132446411 | 0.376227121 | 0.706748054 | 0.958469206 |
| 0.333980828 | -0.376175738 | 0.706786251 | 0.958469206 |
| 0.204211704 | -0.376111742 | 0.706833826 | 0.958469206 |
| 3.232456106 | -0.3760302 | 0.706894445 | 0.958469206 |
| 0.185177452 | 0.37602216 | 0.706900421 | 0.958469206 |
| 0.53041791 | 0.37600728 | 0.706911484 | 0.958469206 |
| 2.095423258 | -0.37598409 | 0.706928724 | 0.958469206 |
| 0.454563315 | 0.375977354 | 0.706933732 | 0.958469206 |
| 0.893890995 | -0.37595793 | 0.706948173 | 0.958469206 |
| 0.340850182 | 0.375932916 | 0.706966769 | 0.958469206 |
| 0.349733865 | -0.375849152 | 0.707029044 | 0.958469206 |
| 0.150288 | 0.37584889 | 0.707029239 | 0.958469206 |
| 0.345621717 | -0.375793163 | 0.707070671 | 0.958469206 |
| 0.309139169 | -0.375719522 | 0.707125423 | 0.958469206 |
| 1.257716951 | -0.375638098 | 0.707185964 | 0.958469206 |
| 0.166656215 | 0.375619578 | 0.707199734 | 0.958469206 |
| 3.23095986 | 0.375573729 | 0.707233824 | 0.958469206 |
| 0.494441933 | -0.375548686 | 0.707252445 | 0.958469206 |
| 3.234894026 | -0.375490628 | 0.707295615 | 0.958469206 |
| 1.544096587 | 0.375477378 | 0.707305467 | 0.958469206 |
| 0.432520379 | -0.375466986 | 0.707313195 | 0.958469206 |
| 1.121941348 | -0.375449264 | 0.707326372 | 0.958469206 |
| 1.102426726 | -0.375435005 | 0.707336975 | 0.958469206 |
| 0.468478288 | 0.375412741 | 0.707353531 | 0.958469206 |
| 0.466629525 | -0.375394933 | 0.707366772 | 0.958469206 |
| 2.699937303 | 0.375361194 | 0.707391861 | 0.958469206 |
| 2.699937303 | 0.375361194 | 0.707391861 | 0.958469206 |
| 0.772794176 | 0.375335177 | 0.707411208 | 0.958469206 |
| 0.713522912 | -0.375318999 | 0.707423238 | 0.958469206 |
| 3.229575758 | -0.37531585 | 0.70742558 | 0.958469206 |
| 0.096433401 | 0.375312578 | 0.707428013 | 0.958469206 |
| 0.130972399 | 0.37530946 | 0.707430331 | 0.958469206 |

| | | | |
|---|---|---|---|
| 0.284752063 | 0.375248738 | 0.707475486 | 0.958486417 |
| 2.76055263 | -0.375228975 | 0.707490183 | 0.958486417 |
| 0.146911719 | 0.375106977 | 0.707580908 | 0.95851943 |
| 0.162105458 | 0.3750024 | 0.707658681 | 0.95851943 |
| 1.109039184 | 0.374982571 | 0.707673429 | 0.95851943 |
| 0.14489585 | 0.374963516 | 0.7076876 | 0.95851943 |
| 0.768437685 | -0.374948734 | 0.707698594 | 0.95851943 |
| 0.21990211 | -0.37489668 | 0.707737308 | 0.95851943 |
| 0.16725097 | -0.374874804 | 0.707753578 | 0.95851943 |
| 0.50168261 | -0.374832143 | 0.707785307 | 0.95851943 |
| 1.13395306 | 0.37481104 | 0.707801003 | 0.95851943 |
| 0.2110442 | 0.374789409 | 0.707817092 | 0.95851943 |
| 0.232402791 | -0.374784591 | 0.707820675 | 0.95851943 |
| 0.138024144 | -0.374778327 | 0.707825334 | 0.95851943 |
| 0.163686205 | -0.374731499 | 0.707860164 | 0.95851943 |
| 0.678218721 | -0.374722571 | 0.707866804 | 0.95851943 |
| 1.190300516 | -0.374712989 | 0.707873931 | 0.95851943 |
| 0.327708318 | -0.374675611 | 0.707901733 | 0.95851943 |
| 3.236415904 | 0.37458935 | 0.707965895 | 0.95851943 |
| 0.49924605 | -0.374504504 | 0.708029006 | 0.95851943 |
| 1.093038933 | 0.374476267 | 0.708050011 | 0.95851943 |
| 1.095737362 | 0.374474985 | 0.708050964 | 0.95851943 |
| 0.407284894 | 0.374471992 | 0.708053191 | 0.95851943 |
| 1.563082284 | -0.374459892 | 0.708062191 | 0.95851943 |
| 1.61500793 | 0.374430852 | 0.708083793 | 0.95851943 |
| 2.620640643 | -0.374414472 | 0.708095978 | 0.95851943 |
| 0.168206333 | 0.374381236 | 0.708120701 | 0.95851943 |
| 0.299795949 | -0.374358802 | 0.708137389 | 0.95851943 |
| 0.292799497 | 0.374340397 | 0.708151081 | 0.95851943 |
| 2.179022124 | -0.374289429 | 0.708188996 | 0.95853884 |
| 0.439945122 | 0.374224878 | 0.708237017 | 0.958551395 |
| 1.021521529 | 0.374183385 | 0.708267885 | 0.958551395 |
| 0.611877633 | 0.374088516 | 0.708338462 | 0.958551395 |
| 1.538476694 | -0.374065071 | 0.708355905 | 0.958551395 |
| 3.241175162 | 0.374053648 | 0.708364403 | 0.958551395 |
| 0.389909819 | -0.374052955 | 0.708364919 | 0.958551395 |
| 1.203725133 | 0.37399636 | 0.708407024 | 0.958551395 |
| 0.677209157 | -0.373954448 | 0.708438206 | 0.958551395 |
| 0.35016924 | 0.373930174 | 0.708456267 | 0.958551395 |
| 0.398507241 | 0.373916673 | 0.708466312 | 0.958551395 |
| 0.348563419 | -0.37380793 | 0.708547219 | 0.958551395 |
| 2.738244597 | -0.3737992 | 0.708553715 | 0.958551395 |
| 0.361096871 | -0.373789992 | 0.708560566 | 0.958551395 |
| 0.262014876 | 0.373783518 | 0.708565383 | 0.958551395 |
| 0.353269641 | 0.373760658 | 0.708582392 | 0.958551395 |

| | | | |
|---|---|---|---|
| 0.406731311 | 0.373743708 | 0.708595004 | 0.958551395 |
| 2.086298836 | 0.373738252 | 0.708599064 | 0.958551395 |
| 0.760725725 | 0.373644448 | 0.70866886 | 0.958559174 |
| 2.693393269 | -0.373635112 | 0.708675807 | 0.958559174 |
| 0.230140521 | 0.373616036 | 0.708690002 | 0.958559174 |
| 0.308131173 | 0.373586921 | 0.708711666 | 0.958559174 |
| 0.811270764 | 0.373572099 | 0.708722695 | 0.958559174 |
| 3.228122637 | -0.373421721 | 0.708834596 | 0.95867863 |
| 2.06332487 | 0.373303159 | 0.708922825 | 0.958766066 |
| 0.18699892 | 0.373140137 | 0.709044148 | 0.958861889 |
| 2.554688253 | 0.373112886 | 0.709064429 | 0.958861889 |
| 2.554688253 | 0.373112886 | 0.709064429 | 0.958861889 |
| 0.355810412 | -0.3730248 | 0.709129986 | 0.958918648 |
| 0.518521275 | -0.372935783 | 0.709196239 | 0.958972199 |
| 0.269394213 | -0.372885604 | 0.709233587 | 0.958972199 |
| 2.09977729 | 0.372814603 | 0.709286433 | 0.958972199 |
| 0.184656354 | -0.372721735 | 0.709355558 | 0.958972199 |
| 2.65231563 | 0.37271326 | 0.709361866 | 0.958972199 |
| 0.190520749 | 0.372683461 | 0.709384047 | 0.958972199 |
| 0.345676049 | 0.372675966 | 0.709389626 | 0.958972199 |
| 2.726037576 | -0.372669859 | 0.709394172 | 0.958972199 |
| 3.232523909 | 0.372633255 | 0.709421419 | 0.958972199 |
| 0.440881576 | -0.372511044 | 0.709512391 | 0.958972199 |
| 0.257708769 | -0.372434331 | 0.709569497 | 0.958972199 |
| 0.120504647 | 0.372420966 | 0.709579446 | 0.958972199 |
| 0.174182656 | 0.372403379 | 0.709592539 | 0.958972199 |
| 0.342722725 | 0.372265248 | 0.70969537 | 0.958972199 |
| 0.267445469 | -0.372247948 | 0.70970825 | 0.958972199 |
| 0.179763928 | 0.372224343 | 0.709725823 | 0.958972199 |
| 2.129021706 | -0.372184153 | 0.709755744 | 0.958972199 |
| 1.148627313 | 0.372172948 | 0.709764086 | 0.958972199 |
| 0.26934583 | -0.37215854 | 0.709774813 | 0.958972199 |
| 0.44650161 | -0.372143237 | 0.709786206 | 0.958972199 |
| 0.310275892 | 0.372114752 | 0.709807413 | 0.958972199 |
| 2.021017614 | 0.372103505 | 0.709815787 | 0.958972199 |
| 0.384711599 | 0.372042342 | 0.709861324 | 0.958972199 |
| 0.384711599 | 0.372042342 | 0.709861324 | 0.958972199 |
| 0.384711599 | 0.372042342 | 0.709861324 | 0.958972199 |
| 0.384711599 | 0.372042342 | 0.709861324 | 0.958972199 |
| 2.694742334 | -0.372019753 | 0.709878143 | 0.958972199 |
| 0.316721694 | 0.371986592 | 0.709902832 | 0.958972199 |
| 0.761131265 | 0.371984667 | 0.709904265 | 0.958972199 |
| 0.308640404 | 0.371934886 | 0.70994133 | 0.958972199 |
| 0.83444521 | 0.371901296 | 0.70996634 | 0.958972199 |
| 1.558235543 | 0.371826039 | 0.710022375 | 0.958972199 |

| | | | |
|---|---|---|---|
| 2.097158877 | -0.371816873 | 0.7100292 | 0.958972199 |
| 0.281936603 | -0.371805574 | 0.710037613 | 0.958972199 |
| 2.658275607 | 0.371786808 | 0.710051587 | 0.958972199 |
| 0.670311349 | 0.371776965 | 0.710058915 | 0.958972199 |
| 0.565097171 | 0.371742064 | 0.710084904 | 0.958972199 |
| 2.659507376 | -0.371736586 | 0.710088983 | 0.958972199 |
| 0.339091689 | 0.371731595 | 0.710092699 | 0.958972199 |
| 0.541353205 | -0.371704277 | 0.71011304 | 0.958972199 |
| 0.17399813 | 0.371634605 | 0.71016492 | 0.959010407 |
| 0.611005081 | 0.371559434 | 0.710220897 | 0.959054144 |
| 0.764313617 | -0.3713864 | 0.710349754 | 0.95910031 |
| 0.574207519 | 0.371351907 | 0.710375441 | 0.95910031 |
| 0.189049628 | 0.371348047 | 0.710378316 | 0.95910031 |
| 1.068854967 | -0.371220077 | 0.710473621 | 0.95910031 |
| 3.23640358 | -0.371203833 | 0.710485718 | 0.95910031 |
| 0.277324766 | -0.371178225 | 0.71050479 | 0.95910031 |
| 1.683979994 | 0.371161969 | 0.710516897 | 0.95910031 |
| 1.684388933 | -0.371133939 | 0.710537774 | 0.95910031 |
| 0.565084181 | 0.371081579 | 0.710576771 | 0.95910031 |
| 1.629073182 | -0.371081545 | 0.710576796 | 0.95910031 |
| 0.44367567 | 0.371073587 | 0.710582724 | 0.95910031 |
| 0.172016099 | 0.371054809 | 0.710596709 | 0.95910031 |
| 1.754520554 | 0.371025751 | 0.710618352 | 0.95910031 |
| 0.217713189 | 0.371021488 | 0.710621527 | 0.95910031 |
| 1.636299197 | 0.370946821 | 0.710677141 | 0.95910031 |
| 0.309690977 | -0.370943126 | 0.710679893 | 0.95910031 |
| 0.198551 | -0.370881549 | 0.710725758 | 0.95910031 |
| 0.505573538 | 0.370862815 | 0.710739713 | 0.95910031 |
| 0.572960849 | 0.370855758 | 0.710744969 | 0.95910031 |
| 0.265152548 | 0.370807925 | 0.710780598 | 0.95910031 |
| 3.232679352 | 0.37080778 | 0.710780706 | 0.95910031 |
| 2.674479013 | 0.370765165 | 0.71081245 | 0.95910031 |
| 3.237821861 | 0.370763633 | 0.71081359 | 0.95910031 |
| 3.235746877 | 0.370731437 | 0.710837573 | 0.95910031 |
| 0.2269254 | -0.370721706 | 0.710844821 | 0.95910031 |
| 3.233708892 | -0.370422977 | 0.711067356 | 0.959363729 |
| 1.028359566 | 0.370380206 | 0.71109922 | 0.959363729 |
| 0.709174073 | -0.370301259 | 0.711158036 | 0.959363729 |
| 0.709174073 | -0.370301259 | 0.711158036 | 0.959363729 |
| 0.709174073 | -0.370301259 | 0.711158036 | 0.959363729 |
| 0.581785717 | -0.370244949 | 0.711199988 | 0.959379294 |
| 0.246427932 | -0.370213164 | 0.711223669 | 0.959379294 |
| 1.199704467 | -0.370150673 | 0.711270227 | 0.959379294 |
| 0.224315118 | 0.370137264 | 0.711280218 | 0.959379294 |
| 1.546533427 | -0.370127416 | 0.711287555 | 0.959379294 |

| | | | |
| --- | --- | --- | --- |
| 0.079817586 | 0.369997623 | 0.711384262 | 0.959477901 |
| 0.064957669 | -0.369920395 | 0.711441805 | 0.959499285 |
| 0.591238571 | 0.369913 | 0.711447315 | 0.959499285 |
| 0.644122886 | 0.369870162 | 0.711479234 | 0.959510505 |
| 3.229733802 | 0.369629212 | 0.711658782 | 0.959720812 |
| 0.373114423 | 0.369595609 | 0.711683823 | 0.959722749 |
| 2.68094665 | -0.369439095 | 0.711800462 | 0.959798891 |
| 0.324603604 | -0.36941891 | 0.711815505 | 0.959798891 |
| 0.308814489 | 0.369333458 | 0.711879189 | 0.959798891 |
| 0.091517696 | 0.369333128 | 0.711879436 | 0.959798891 |
| 0.386490286 | 0.369331509 | 0.711880642 | 0.959798891 |
| 0.642990775 | -0.369329787 | 0.711881926 | 0.959798891 |
| 1.226421606 | -0.369289065 | 0.711912276 | 0.959807982 |
| 1.610287542 | -0.369249974 | 0.71194141 | 0.959815433 |
| 0.186782519 | -0.369181183 | 0.711992681 | 0.959852728 |
| 0.309581974 | -0.369111865 | 0.712044346 | 0.959888295 |
| 0.537769985 | -0.369060188 | 0.712082863 | 0.959888295 |
| 1.087991492 | 0.36905076 | 0.71208989 | 0.959888295 |
| 0.26034911 | 0.368986732 | 0.712137615 | 0.959920802 |
| 0.106598078 | -0.368881998 | 0.712215682 | 0.959968971 |
| 0.566162265 | -0.368875438 | 0.712220572 | 0.959968971 |
| 0.309000631 | 0.368813051 | 0.712267076 | 0.959999827 |
| 0.267263265 | -0.368723787 | 0.712333616 | 0.960055932 |
| 0.514660487 | 0.368642829 | 0.712393968 | 0.960055932 |
| 0.622823567 | -0.368637116 | 0.712398226 | 0.960055932 |
| 2.712975288 | 0.368562704 | 0.712453699 | 0.960055932 |
| 0.742921309 | -0.368510975 | 0.712492263 | 0.960055932 |
| 2.041819144 | -0.368506114 | 0.712495887 | 0.960055932 |
| 0.653375687 | 0.368503446 | 0.712497876 | 0.960055932 |
| 0.323428286 | -0.368448521 | 0.712538824 | 0.960055932 |
| 1.6452311 | -0.368396898 | 0.71257731 | 0.960055932 |
| 3.232892522 | -0.368381349 | 0.712588903 | 0.960055932 |
| 1.02678253 | 0.36836649 | 0.712599981 | 0.960055932 |
| 0.294481727 | -0.368306549 | 0.71264467 | 0.960055932 |
| 0.7370891 | -0.368294095 | 0.712653955 | 0.960055932 |
| 2.125228767 | -0.368260244 | 0.712679194 | 0.960055932 |
| 0.613719538 | 0.368189533 | 0.712731915 | 0.960055932 |
| 2.658667552 | -0.368188141 | 0.712732953 | 0.960055932 |
| 0.412046613 | 0.368172713 | 0.712744455 | 0.960055932 |
| 0.595478112 | -0.36817143 | 0.712745412 | 0.960055932 |
| 0.356357585 | -0.368100631 | 0.7127982 | 0.960055932 |
| 2.07711366 | 0.368092134 | 0.712804536 | 0.960055932 |
| 0.159066878 | -0.368080757 | 0.712813019 | 0.960055932 |
| 0.547565135 | 0.368060412 | 0.712828188 | 0.960055932 |
| 3.228760531 | -0.367904098 | 0.712944745 | 0.960162426 |

| | | | |
|---|---|---|---|
| 0.663416128 | 0.367891029 | 0.71295449 | 0.960162426 |
| 1.3336658 | -0.367853779 | 0.712982266 | 0.960168029 |
| 0.573124483 | -0.367733642 | 0.713071853 | 0.960202628 |
| 0.612941706 | -0.367596656 | 0.713174009 | 0.960202628 |
| 0.499779308 | 0.367589626 | 0.713179251 | 0.960202628 |
| 1.590870661 | -0.36756766 | 0.713195633 | 0.960202628 |
| 0.205494343 | 0.367558748 | 0.713202279 | 0.960202628 |
| 2.685109666 | -0.367538239 | 0.713217574 | 0.960202628 |
| 0.486684859 | 0.367521677 | 0.713229926 | 0.960202628 |
| 0.333207532 | -0.367519985 | 0.713231187 | 0.960202628 |
| 2.054902707 | -0.367487967 | 0.713255066 | 0.960202628 |
| 2.644313899 | 0.367480567 | 0.713260584 | 0.960202628 |
| 0.150799797 | 0.367451826 | 0.71328202 | 0.960202628 |
| 0.226911056 | 0.367439306 | 0.713291357 | 0.960202628 |
| 1.130360388 | -0.367334891 | 0.713369231 | 0.960275665 |
| 0.117831125 | -0.367250441 | 0.713432217 | 0.960285469 |
| 0.775845524 | -0.367196866 | 0.713472177 | 0.960285469 |
| 0.13340852 | 0.3671951 | 0.713473494 | 0.960285469 |
| 0.342414737 | 0.367183456 | 0.713482179 | 0.960285469 |
| 0.630339926 | 0.367127073 | 0.713524234 | 0.960285469 |
| 2.216012784 | 0.367111241 | 0.713536043 | 0.960285469 |
| 0.159037689 | 0.367060545 | 0.713573857 | 0.960285469 |
| 0.26018195 | 0.367033587 | 0.713593965 | 0.960285469 |
| 0.483386465 | -0.36697944 | 0.713634354 | 0.960285469 |
| 0.281753198 | -0.366931614 | 0.71367003 | 0.960285469 |
| 0.841370169 | -0.366916667 | 0.713681178 | 0.960285469 |
| 2.663431471 | 0.366908184 | 0.713687507 | 0.960285469 |
| 0.528121607 | -0.36683912 | 0.713739025 | 0.960285469 |
| 0.646811105 | 0.366790258 | 0.713775475 | 0.960285469 |
| 1.108664031 | -0.366732692 | 0.713818419 | 0.960285469 |
| 1.141978905 | -0.366702335 | 0.713841065 | 0.960285469 |
| 0.057739742 | 0.3666987 | 0.713843777 | 0.960285469 |
| 0.109531741 | 0.366674635 | 0.713861729 | 0.960285469 |
| 0.739188523 | 0.366628751 | 0.713895959 | 0.960285469 |
| 2.699165358 | -0.366620388 | 0.713902198 | 0.960285469 |
| 0.130212122 | 0.366587543 | 0.713926702 | 0.960285469 |
| 1.164598886 | 0.366585386 | 0.71392831 | 0.960285469 |
| 1.93453257 | -0.366496509 | 0.713994617 | 0.960285469 |
| 0.466145679 | 0.366488566 | 0.714000543 | 0.960285469 |
| 0.625012566 | -0.366488536 | 0.714000566 | 0.960285469 |
| 0.304104388 | 0.366482777 | 0.714004862 | 0.960285469 |
| 2.201191953 | -0.366470239 | 0.714014216 | 0.960285469 |
| 3.230042213 | 0.366346213 | 0.714106749 | 0.960353434 |
| 0.278566869 | -0.366339187 | 0.714111992 | 0.960353434 |
| 0.188208954 | -0.366155839 | 0.714248793 | 0.960471133 |

| | | | |
|---|---|---|---|
| 0.191593299 | -0.366131979 | 0.714266596 | 0.960471133 |
| 0.510591849 | 0.366063154 | 0.714317951 | 0.960471133 |
| 1.493762212 | -0.365996902 | 0.714367388 | 0.960471133 |
| 0.642306411 | 0.365995602 | 0.714368357 | 0.960471133 |
| 0.342106925 | 0.365966955 | 0.714389734 | 0.960471133 |
| 0.21554962 | 0.365936621 | 0.714412369 | 0.960471133 |
| 0.164785444 | -0.365881654 | 0.714453387 | 0.960471133 |
| 0.199150135 | -0.365862665 | 0.714467557 | 0.960471133 |
| 0.202294953 | 0.365855435 | 0.714472952 | 0.960471133 |
| 1.233852699 | -0.365773184 | 0.714534331 | 0.960471133 |
| 0.146803522 | 0.365749382 | 0.714552094 | 0.960471133 |
| 0.435273194 | 0.365740629 | 0.714558626 | 0.960471133 |
| 1.028444337 | 0.365726125 | 0.714569449 | 0.960471133 |
| 3.228095801 | 0.365721793 | 0.714572682 | 0.960471133 |
| 0.352770435 | 0.365675397 | 0.714607307 | 0.960471133 |
| 0.801183213 | -0.365669811 | 0.714611476 | 0.960471133 |
| 3.228147892 | -0.365621389 | 0.714647613 | 0.960471133 |
| 0.202596798 | 0.365620397 | 0.714648353 | 0.960471133 |
| 0.232355765 | 0.365526858 | 0.714718162 | 0.960478788 |
| 0.710204479 | 0.365518402 | 0.714724473 | 0.960478788 |
| 1.750548853 | 0.365496571 | 0.714740766 | 0.960478788 |
| 0.45246803 | 0.365486153 | 0.714748542 | 0.960478788 |
| 0.280162744 | 0.365411396 | 0.714804336 | 0.96050442 |
| 0.649580776 | 0.36539729 | 0.714814864 | 0.96050442 |
| 2.119983823 | 0.365276584 | 0.714904956 | 0.960593731 |
| 0.110315192 | 0.365203272 | 0.714959676 | 0.960627988 |
| 1.085680521 | -0.365151553 | 0.71499828 | 0.960627988 |
| 0.186434632 | -0.365115718 | 0.715025028 | 0.960627988 |
| 3.231982292 | 0.36500268 | 0.715109406 | 0.960627988 |
| 0.659216503 | -0.364985628 | 0.715122135 | 0.960627988 |
| 0.448345711 | -0.364977435 | 0.71512825 | 0.960627988 |
| 1.248521373 | 0.364941805 | 0.715154847 | 0.960627988 |
| 0.263231752 | -0.364878024 | 0.71520246 | 0.960627988 |
| 3.239305809 | -0.364873624 | 0.715205744 | 0.960627988 |
| 2.12364453 | -0.36484492 | 0.715227172 | 0.960627988 |
| 1.063082066 | 0.364828065 | 0.715239754 | 0.960627988 |
| 0.683504401 | 0.364817128 | 0.715247919 | 0.960627988 |
| 0.284847537 | 0.364744875 | 0.715301858 | 0.960627988 |
| 1.581211017 | 0.364738548 | 0.715306581 | 0.960627988 |
| 0.336455636 | 0.364734507 | 0.715309598 | 0.960627988 |
| 0.448011382 | 0.364720845 | 0.715319797 | 0.960627988 |
| 2.718838857 | 0.364704351 | 0.715332111 | 0.960627988 |
| 1.057318074 | 0.364582049 | 0.715423417 | 0.960715591 |
| 0.340442402 | -0.364481122 | 0.715498768 | 0.960715591 |
| 1.553491842 | -0.364476973 | 0.715501866 | 0.960715591 |

| | | | |
|---|---|---|---|
| 2.073490949 | 0.364429481 | 0.715537324 | 0.960715591 |
| 2.134511234 | 0.364379218 | 0.715574852 | 0.960715591 |
| 0.177090824 | 0.364300887 | 0.715633338 | 0.960715591 |
| 3.229713566 | -0.364296788 | 0.715636398 | 0.960715591 |
| 0.159762576 | 0.364287463 | 0.715643361 | 0.960715591 |
| 1.670873127 | -0.364239508 | 0.715679167 | 0.960715591 |
| 2.096440305 | -0.364221737 | 0.715692437 | 0.960715591 |
| 3.230252169 | 0.364217799 | 0.715695376 | 0.960715591 |
| 0.785701464 | 0.364203278 | 0.715706219 | 0.960715591 |
| 0.521585603 | -0.364163906 | 0.715735618 | 0.960715591 |
| 2.115910462 | -0.364146178 | 0.715748855 | 0.960715591 |
| 0.105574354 | 0.364142259 | 0.715751782 | 0.960715591 |
| 0.647708888 | 0.364108488 | 0.715776999 | 0.960717721 |
| 0.170733186 | 0.36399613 | 0.715860899 | 0.960798615 |
| 0.65178853 | -0.363957649 | 0.715889635 | 0.960805466 |
| 1.089781413 | -0.36389112 | 0.715939316 | 0.960808513 |
| 0.409982918 | 0.363871181 | 0.715954206 | 0.960808513 |
| 0.702671255 | -0.363859673 | 0.7159628 | 0.960808513 |
| 1.231749725 | -0.363772764 | 0.716027703 | 0.960863896 |
| 2.073835987 | 0.363713944 | 0.71607163 | 0.960881443 |
| 0.449297361 | -0.363691965 | 0.716088044 | 0.960881443 |
| 1.603449135 | 0.363657862 | 0.716113513 | 0.960883906 |
| 0.405344296 | 0.363615437 | 0.716145198 | 0.960894708 |
| 0.403237192 | 0.36350047 | 0.716231062 | 0.960920999 |
| 0.136398607 | -0.36349883 | 0.716232287 | 0.960920999 |
| 0.17724274 | -0.363429106 | 0.716284363 | 0.960920999 |
| 0.119246862 | -0.36341347 | 0.716296041 | 0.960920999 |
| 0.634845115 | -0.363413061 | 0.716296347 | 0.960920999 |
| 2.20772081 | -0.363345396 | 0.716346886 | 0.960920999 |
| 2.644968335 | 0.363337625 | 0.71635269 | 0.960920999 |
| 0.470619663 | 0.363310575 | 0.716372895 | 0.960920999 |
| 2.760655247 | 0.363304409 | 0.7163775 | 0.960920999 |
| 3.232146383 | -0.363269052 | 0.716403909 | 0.960924721 |
| 0.366395157 | 0.363234932 | 0.716429395 | 0.960927204 |
| 0.344622322 | -0.363133301 | 0.71650531 | 0.960997324 |
| 0.271852651 | -0.36298319 | 0.716617442 | 0.961115776 |
| 0.449345367 | -0.362910008 | 0.716672111 | 0.961115776 |
| 1.175996157 | 0.362893782 | 0.716684232 | 0.961115776 |
| 2.653136801 | -0.362888495 | 0.716688182 | 0.961115776 |
| 0.173739265 | 0.362819378 | 0.716739815 | 0.961153317 |
| 0.076190687 | -0.362784829 | 0.716765625 | 0.961156227 |
| 1.63629664 | 0.362737591 | 0.716800916 | 0.9611708 |
| 1.140340831 | -0.362706995 | 0.716823774 | 0.9611708 |
| 0.1783768 | -0.362656355 | 0.716861607 | 0.96118983 |
| 2.145325697 | -0.362582758 | 0.716916592 | 0.961190123 |

| | | | |
|---|---|---|---|
| 1.638218719 | -0.362536051 | 0.716951488 | 0.961190123 |
| 0.487454262 | 0.362518391 | 0.716964683 | 0.961190123 |
| 1.022707321 | -0.362510827 | 0.716970335 | 0.961190123 |
| 0.101320135 | 0.362484775 | 0.716989799 | 0.961190123 |
| 0.610245644 | 0.362466209 | 0.717003671 | 0.961190123 |
| 0.514921726 | -0.362415094 | 0.717041862 | 0.96120952 |
| 1.583431751 | -0.362376495 | 0.717070702 | 0.96120952 |
| 0.371387873 | 0.362302306 | 0.717126135 | 0.96120952 |
| 2.683091679 | -0.362296333 | 0.717130598 | 0.96120952 |
| 2.182113795 | 0.36228864 | 0.717136346 | 0.96120952 |
| 0.203363552 | 0.362202312 | 0.717200852 | 0.961217734 |
| 0.296909884 | 0.36218328 | 0.717215074 | 0.961217734 |
| 0.204784743 | 0.362170068 | 0.717224945 | 0.961217734 |
| 0.633541275 | 0.362138615 | 0.717248449 | 0.961217734 |
| 0.316205175 | 0.362040738 | 0.717321588 | 0.961217734 |
| 0.236359631 | 0.362016677 | 0.717339568 | 0.961217734 |
| 0.436442105 | 0.361947262 | 0.717391441 | 0.961217734 |
| 0.157233955 | 0.361946902 | 0.71739171 | 0.961217734 |
| 0.792444879 | 0.36190061 | 0.717426304 | 0.961217734 |
| 0.276535996 | 0.361784959 | 0.717512733 | 0.961217734 |
| 0.252155826 | -0.361778759 | 0.717517367 | 0.961217734 |
| 0.242985439 | -0.361738812 | 0.717547221 | 0.961217734 |
| 1.13834125 | -0.36172293 | 0.71755909 | 0.961217734 |
| 2.15585957 | -0.3616874 | 0.717585644 | 0.961217734 |
| 0.992103855 | 0.361685529 | 0.717587042 | 0.961217734 |
| 0.292630212 | 0.361662109 | 0.717604546 | 0.961217734 |
| 0.122454835 | -0.361659188 | 0.717606729 | 0.961217734 |
| 0.168215099 | 0.361657309 | 0.717608133 | 0.961217734 |
| 0.301924425 | 0.361657104 | 0.717608286 | 0.961217734 |
| 0.455658628 | -0.361647712 | 0.717615306 | 0.961217734 |
| 0.307818833 | 0.361604166 | 0.717647851 | 0.96122966 |
| 0.292546147 | -0.361502895 | 0.717723541 | 0.961254349 |
| 0.074776949 | 0.361497714 | 0.717727414 | 0.961254349 |
| 2.702491264 | -0.361455293 | 0.71775912 | 0.961254349 |
| 2.131739486 | -0.361452974 | 0.717760854 | 0.961254349 |
| 0.371429092 | -0.3613131 | 0.717865402 | 0.961358597 |
| 0.260114343 | 0.361285563 | 0.717885985 | 0.961358597 |
| 3.238071719 | 0.36119041 | 0.71795711 | 0.961407826 |
| 2.676083762 | -0.361167923 | 0.71797392 | 0.961407826 |
| 0.771485114 | 0.361100018 | 0.71802468 | 0.961407826 |
| 0.518724394 | -0.361095007 | 0.718028426 | 0.961407826 |
| 3.239679546 | 0.361067824 | 0.718048745 | 0.961407826 |
| 2.670335821 | -0.361046584 | 0.718064623 | 0.961407826 |
| 0.166186133 | -0.360985557 | 0.718110244 | 0.961437247 |
| 0.245726181 | 0.360894692 | 0.718178172 | 0.96149653 |

| | | | |
|---|---|---|---|
| 0.394456673 | 0.360709842 | 0.718316367 | 0.961501155 |
| 1.390165888 | 0.360701983 | 0.718322242 | 0.961501155 |
| 0.075527386 | -0.360669574 | 0.718346473 | 0.961501155 |
| 1.146596088 | 0.360650925 | 0.718360415 | 0.961501155 |
| 0.782497565 | 0.360646372 | 0.718363819 | 0.961501155 |
| 1.680415727 | 0.360619424 | 0.718383967 | 0.961501155 |
| 0.153604101 | 0.360614703 | 0.718387497 | 0.961501155 |
| 0.321018431 | -0.36060741 | 0.718392949 | 0.961501155 |
| 0.142445895 | -0.360571473 | 0.718419818 | 0.961501155 |
| 1.684680907 | 0.360512491 | 0.718463918 | 0.961501155 |
| 2.136288251 | 0.36049722 | 0.718475335 | 0.961501155 |
| 1.190877028 | -0.360480246 | 0.718488026 | 0.961501155 |
| 0.54285192 | -0.360478867 | 0.718489057 | 0.961501155 |
| 2.088264294 | 0.360431116 | 0.718524761 | 0.961506971 |
| 0.358708798 | -0.360393349 | 0.718553 | 0.961506971 |
| 0.161296124 | -0.36037817 | 0.718564349 | 0.961506971 |
| 2.686175359 | 0.360333421 | 0.718597809 | 0.961520099 |
| 0.265305779 | 0.360276784 | 0.718640159 | 0.961532487 |
| 2.189247135 | 0.360257785 | 0.718654366 | 0.961532487 |
| 0.522733243 | -0.360150593 | 0.71873452 | 0.961580124 |
| 0.718454353 | -0.360079803 | 0.718787456 | 0.961580124 |
| 1.122395866 | 0.360031972 | 0.718823224 | 0.961580124 |
| 0.373790396 | -0.360022001 | 0.718830681 | 0.961580124 |
| 0.688638807 | -0.360002097 | 0.718845566 | 0.961580124 |
| 3.227966162 | 0.359892118 | 0.718927812 | 0.961580124 |
| 0.525300749 | -0.359889422 | 0.718929828 | 0.961580124 |
| 0.156090057 | 0.359853239 | 0.718956888 | 0.961580124 |
| 0.339372434 | 0.359852254 | 0.718957624 | 0.961580124 |
| 1.370725989 | -0.359829366 | 0.718974741 | 0.961580124 |
| 0.759943157 | 0.35981485 | 0.718985597 | 0.961580124 |
| 0.123718711 | 0.359807032 | 0.718991444 | 0.961580124 |
| 2.145101575 | 0.359799033 | 0.718997426 | 0.961580124 |
| 0.492866253 | 0.359754361 | 0.719030836 | 0.961593175 |
| 1.094439534 | 0.359544254 | 0.719187978 | 0.961771694 |
| 0.244245795 | 0.359443019 | 0.719263698 | 0.961813603 |
| 3.232257331 | 0.3594391 | 0.719266629 | 0.961813603 |
| 0.515244521 | 0.359407437 | 0.719290312 | 0.961813639 |
| 0.329165788 | 0.359368369 | 0.719319534 | 0.961821081 |
| 2.708787204 | 0.359282413 | 0.719383829 | 0.961875419 |
| 1.490531287 | 0.35922415 | 0.719427412 | 0.961902059 |
| 0.724571781 | 0.359094425 | 0.719524452 | 0.96200017 |
| 1.379808669 | -0.35900937 | 0.719588079 | 0.962036534 |
| 1.094032161 | -0.358994807 | 0.719598974 | 0.962036534 |
| 0.528222561 | 0.358899834 | 0.719670024 | 0.962080993 |
| 0.284267221 | -0.358887095 | 0.719679554 | 0.962080993 |

| | | | |
|---|---|---|---|
| 0.763239292 | 0.358817882 | 0.719731335 | 0.96211858 |
| 0.105511907 | -0.35875791 | 0.719776202 | 0.962146924 |
| 2.08128513 | 0.35872368 | 0.719801812 | 0.962149524 |
| 0.758068426 | 0.358685917 | 0.719830065 | 0.962155658 |
| 1.044099944 | 0.358555742 | 0.719927461 | 0.962231925 |
| 3.228229059 | 0.358546273 | 0.719934546 | 0.962231925 |
| 0.506205865 | 0.358514761 | 0.719958124 | 0.962231925 |
| 0.704763164 | -0.358479867 | 0.719984232 | 0.962235188 |
| 2.707463714 | -0.358365441 | 0.720069851 | 0.962278261 |
| 0.488663795 | 0.358342535 | 0.72008699 | 0.962278261 |
| 0.456585531 | 0.358316859 | 0.720106203 | 0.962278261 |
| 1.019385981 | -0.358310273 | 0.720111131 | 0.962278261 |
| 2.687782162 | 0.358057026 | 0.720300638 | 0.962332418 |
| 0.311328785 | 0.358050872 | 0.720305243 | 0.962332418 |
| 0.210458662 | -0.358021286 | 0.720327384 | 0.962332418 |
| 0.100415898 | 0.357993882 | 0.720347892 | 0.962332418 |
| 3.241334551 | 0.357979299 | 0.720358806 | 0.962332418 |
| 0.454321094 | -0.357954785 | 0.720377151 | 0.962332418 |
| 1.63656955 | 0.357895607 | 0.720421438 | 0.962332418 |
| 1.134455713 | 0.357880808 | 0.720432514 | 0.962332418 |
| 2.100935995 | -0.357879763 | 0.720433296 | 0.962332418 |
| 0.255818631 | -0.357870464 | 0.720440255 | 0.962332418 |
| 0.303652371 | -0.357868748 | 0.720441539 | 0.962332418 |
| 1.181489148 | 0.357860333 | 0.720447837 | 0.962332418 |
| 2.691242681 | -0.357773382 | 0.720512912 | 0.962332418 |
| 0.112602603 | 0.357751241 | 0.720529483 | 0.962332418 |
| 0.373644422 | -0.357750277 | 0.720530204 | 0.962332418 |
| 0.307585933 | 0.35773342 | 0.720542821 | 0.962332418 |
| 2.152638295 | -0.357718441 | 0.720554031 | 0.962332418 |
| 0.706299944 | -0.357654931 | 0.720601565 | 0.962362088 |
| 1.158335405 | 0.357612055 | 0.720633656 | 0.962362088 |
| 0.243642668 | -0.357593884 | 0.720647256 | 0.962362088 |
| 0.67516738 | -0.357532208 | 0.720693419 | 0.962391713 |
| 0.717423766 | -0.357500995 | 0.720716781 | 0.962391713 |
| 0.759257283 | -0.357450322 | 0.72075471 | 0.962409629 |
| 0.507999266 | 0.357411669 | 0.720783642 | 0.962409629 |
| 0.207008142 | -0.357339904 | 0.72083736 | 0.962409629 |
| 0.219554655 | 0.357302859 | 0.72086509 | 0.962409629 |
| 0.186630272 | 0.357289654 | 0.720874974 | 0.962409629 |
| 0.183866475 | 0.357246416 | 0.72090734 | 0.962409629 |
| 1.557367954 | -0.357232997 | 0.720917386 | 0.962409629 |
| 0.229850203 | 0.357211486 | 0.720933487 | 0.962409629 |
| 0.338252943 | -0.357192151 | 0.720947961 | 0.962409629 |
| 0.874939492 | 0.357132956 | 0.720992274 | 0.962409629 |
| 1.139512647 | -0.357128073 | 0.720995929 | 0.962409629 |

| | | | |
| --- | --- | --- | --- |
| 3.237336514 | 0.357103254 | 0.721014509 | 0.962409629 |
| 2.059705716 | -0.357037054 | 0.721064066 | 0.962409629 |
| 0.081160211 | 0.35702522 | 0.721072925 | 0.962409629 |
| 1.676208778 | -0.356982957 | 0.721104565 | 0.962409629 |
| 0.063449003 | -0.356977124 | 0.721108932 | 0.962409629 |
| 0.233028931 | 0.356926778 | 0.721146622 | 0.96242834 |
| 1.584499649 | -0.356798035 | 0.721243008 | 0.962510059 |
| 1.167631463 | 0.356779943 | 0.721256553 | 0.962510059 |
| 0.395474399 | 0.35663792 | 0.721362886 | 0.962510059 |
| 0.865471768 | -0.356589324 | 0.721399271 | 0.962510059 |
| 1.728822123 | 0.356585788 | 0.721401918 | 0.962510059 |
| 0.098611765 | 0.35656069 | 0.721420711 | 0.962510059 |
| 0.433415466 | -0.356552821 | 0.721426602 | 0.962510059 |
| 0.218228971 | -0.356493616 | 0.721470932 | 0.962510059 |
| 0.546773387 | 0.356477955 | 0.721482659 | 0.962510059 |
| 2.089722887 | 0.356476096 | 0.721484051 | 0.962510059 |
| 0.411444335 | 0.35644673 | 0.721506039 | 0.962510059 |
| 2.671211747 | -0.356430866 | 0.721517918 | 0.962510059 |
| 0.07564791 | -0.356403035 | 0.721538757 | 0.962510059 |
| 0.103077715 | -0.356386068 | 0.721551462 | 0.962510059 |
| 2.709933923 | -0.356370719 | 0.721562955 | 0.962510059 |
| 2.120942137 | -0.356258694 | 0.72164684 | 0.962590375 |
| 1.555923806 | 0.35620269 | 0.721688777 | 0.962596431 |
| 2.084216304 | 0.356116836 | 0.721753069 | 0.962596431 |
| 0.122741786 | -0.35610237 | 0.721763903 | 0.962596431 |
| 0.785301468 | -0.356088233 | 0.721774489 | 0.962596431 |
| 0.616696702 | 0.356075995 | 0.721783654 | 0.962596431 |
| 0.789415533 | -0.356049029 | 0.721803848 | 0.962596431 |
| 2.040665595 | 0.356031322 | 0.721817108 | 0.962596431 |
| 1.652909684 | -0.355898938 | 0.721916251 | 0.962664858 |
| 0.137667909 | -0.35588754 | 0.721924787 | 0.962664858 |
| 3.234790783 | -0.355836903 | 0.721962711 | 0.962664858 |
| 1.157466542 | -0.355824021 | 0.721972359 | 0.962664858 |
| 3.23306492 | 0.355798666 | 0.721991348 | 0.962664858 |
| 2.660557175 | -0.355756668 | 0.722022803 | 0.962664858 |
| 0.4701361 | 0.355741505 | 0.722034159 | 0.962664858 |
| 3.237189972 | 0.355694926 | 0.722069045 | 0.962679802 |
| 0.149491552 | 0.355620778 | 0.722124581 | 0.962722275 |
| 0.26038266 | 0.355533812 | 0.722189719 | 0.962777546 |
| 0.091236148 | -0.355470406 | 0.722237212 | 0.962781785 |
| 0.293305169 | 0.355453422 | 0.722249933 | 0.962781785 |
| 2.137313498 | -0.355434724 | 0.722263939 | 0.962781785 |
| 0.244036868 | 0.355351837 | 0.722326026 | 0.96283298 |
| 0.613197027 | 0.355240118 | 0.722409713 | 0.962898445 |
| 0.353163715 | -0.355208397 | 0.722433475 | 0.962898445 |

| | | | |
| --- | --- | --- | --- |
| 1.663420562 | -0.355184058 | 0.722451707 | 0.962898445 |
| 0.535269325 | -0.355117715 | 0.722501406 | 0.962898445 |
| 0.280192212 | 0.355112291 | 0.722505469 | 0.962898445 |
| 2.683203857 | -0.355096584 | 0.722517236 | 0.962898445 |
| 0.094174647 | 0.354957621 | 0.72262134 | 0.962975947 |
| 0.400255475 | -0.354889205 | 0.722672596 | 0.962975947 |
| 3.230353086 | -0.354886313 | 0.722674763 | 0.962975947 |
| 3.23525255 | 0.354835364 | 0.722712933 | 0.962975947 |
| 0.179718047 | -0.354808033 | 0.72273341 | 0.962975947 |
| 0.154576021 | -0.354751428 | 0.72277582 | 0.962975947 |
| 0.420464067 | -0.354692022 | 0.722820329 | 0.962975947 |
| 0.183816904 | -0.354687338 | 0.722823838 | 0.962975947 |
| 1.046730088 | 0.354638389 | 0.722860513 | 0.962975947 |
| 1.713784547 | 0.354551381 | 0.722925705 | 0.962975947 |
| 2.130840092 | 0.354551034 | 0.722925965 | 0.962975947 |
| 0.312631624 | 0.354512208 | 0.722955057 | 0.962975947 |
| 0.678604132 | -0.354466674 | 0.722989175 | 0.962975947 |
| 1.237052855 | -0.354455592 | 0.722997479 | 0.962975947 |
| 0.557013745 | 0.354454123 | 0.72299858 | 0.962975947 |
| 0.225054581 | 0.354438059 | 0.723010616 | 0.962975947 |
| 0.244592759 | -0.354435102 | 0.723012832 | 0.962975947 |
| 0.226162445 | -0.354374679 | 0.723058108 | 0.962975947 |
| 1.636667246 | -0.354365481 | 0.723065 | 0.962975947 |
| 0.371906402 | -0.354358481 | 0.723070246 | 0.962975947 |
| 1.633359945 | 0.354351098 | 0.723075778 | 0.962975947 |
| 0.641001285 | 0.354323504 | 0.723096455 | 0.962975947 |
| 3.227974714 | -0.354233049 | 0.723164238 | 0.963001263 |
| 1.57802349 | -0.354208616 | 0.723182547 | 0.963001263 |
| 0.231290366 | -0.354203314 | 0.723186521 | 0.963001263 |
| 2.119991893 | -0.354148102 | 0.723227895 | 0.963012184 |
| 0.407421176 | 0.354094601 | 0.723267988 | 0.963012184 |
| 2.639752467 | 0.354048301 | 0.723302685 | 0.963012184 |
| 0.395602203 | -0.354033247 | 0.723313967 | 0.963012184 |
| 1.244314436 | 0.354015578 | 0.723327209 | 0.963012184 |
| 0.153788077 | 0.353994648 | 0.723342894 | 0.963012184 |
| 0.15789121 | 0.353971127 | 0.723360522 | 0.963012184 |
| 0.153818359 | 0.353805517 | 0.723484638 | 0.963027851 |
| 0.146541892 | -0.353753938 | 0.723523296 | 0.963027851 |
| 0.078594676 | -0.353737269 | 0.723535789 | 0.963027851 |
| 1.668301667 | -0.353725365 | 0.723544712 | 0.963027851 |
| 0.345797457 | -0.353715485 | 0.723552116 | 0.963027851 |
| 0.476850814 | -0.353692976 | 0.723568987 | 0.963027851 |
| 2.696457537 | 0.353661676 | 0.723592446 | 0.963027851 |
| 2.708566923 | -0.353656521 | 0.723596311 | 0.963027851 |
| 0.618070637 | 0.353608824 | 0.723632061 | 0.963027851 |

| | | | |
| --- | --- | --- | --- |
| 0.086657294 | -0.353604157 | 0.723635558 | 0.963027851 |
| 0.3182171 | 0.353570576 | 0.723660728 | 0.963027851 |
| 0.185471163 | 0.353539804 | 0.723683794 | 0.963027851 |
| 0.260109266 | 0.353477335 | 0.723730617 | 0.963027851 |
| 0.501904731 | 0.353457481 | 0.7237455 | 0.963027851 |
| 0.187501589 | 0.353408892 | 0.723781921 | 0.963027851 |
| 0.223507729 | 0.353354025 | 0.723823048 | 0.963027851 |
| 1.115968979 | 0.353351867 | 0.723824666 | 0.963027851 |
| 0.285174669 | -0.353340051 | 0.723833523 | 0.963027851 |
| 1.099643179 | 0.353332972 | 0.723838829 | 0.963027851 |
| 0.369850502 | 0.353285538 | 0.723874386 | 0.963027851 |
| 0.55835258 | -0.353254766 | 0.723897453 | 0.963027851 |
| 0.131302835 | 0.353215161 | 0.723927143 | 0.963027851 |
| 0.372512449 | 0.35319252 | 0.723944115 | 0.963027851 |
| 0.25036475 | 0.353169857 | 0.723961105 | 0.963027851 |
| 0.551401412 | 0.353165405 | 0.723964442 | 0.963027851 |
| 1.633901342 | 0.353110508 | 0.724005595 | 0.963045419 |
| 3.233229098 | 0.353064872 | 0.724039807 | 0.963045419 |
| 2.024511556 | 0.353052999 | 0.724048708 | 0.963045419 |
| 3.229775435 | 0.352978606 | 0.724104479 | 0.963088093 |
| 2.684477635 | -0.352901446 | 0.724162327 | 0.963119257 |
| 2.690093091 | 0.352884159 | 0.724175287 | 0.963119257 |
| 0.714276418 | -0.352812414 | 0.724229077 | 0.96315929 |
| 0.738931203 | -0.352763493 | 0.724265755 | 0.963162747 |
| 0.105169558 | 0.352745753 | 0.724279056 | 0.963162747 |
| 0.279131859 | 0.352624393 | 0.724370048 | 0.96324683 |
| 0.383292297 | 0.352598227 | 0.724389667 | 0.96324683 |
| 2.677713174 | -0.352349887 | 0.724575879 | 0.963462933 |
| 0.835163231 | 0.352131941 | 0.724739315 | 0.96363083 |
| 0.571687051 | 0.352118295 | 0.724749548 | 0.96363083 |
| 0.643017865 | -0.351906337 | 0.724908507 | 0.963810663 |
| 1.558279402 | -0.351816316 | 0.724976021 | 0.963868908 |
| 0.168349357 | -0.351763184 | 0.725015871 | 0.963890369 |
| 1.140588266 | -0.351682774 | 0.725076181 | 0.963912624 |
| 0.140278332 | 0.351677647 | 0.725080026 | 0.963912624 |
| 0.792975656 | 0.351580269 | 0.725153065 | 0.963978202 |
| 0.505467643 | 0.35148868 | 0.725221763 | 0.964007395 |
| 2.106538089 | 0.351452978 | 0.725248543 | 0.964007395 |
| 0.569863589 | 0.351392558 | 0.725293865 | 0.964007395 |
| 0.692385449 | -0.351367202 | 0.725312885 | 0.964007395 |
| 0.261257083 | 0.351352519 | 0.725323899 | 0.964007395 |
| 1.200652583 | -0.351330358 | 0.725340523 | 0.964007395 |
| 1.987501131 | 0.351329726 | 0.725340996 | 0.964007395 |
| 1.147035822 | 0.35115552 | 0.725471678 | 0.96414956 |
| 0.308670498 | -0.351114059 | 0.725502781 | 0.964157231 |

| | | | |
|---|---|---|---|
| 0.706991805 | -0.351062623 | 0.725541368 | 0.964157231 |
| 0.26393813 | -0.351031783 | 0.725564505 | 0.964157231 |
| 0.396654165 | 0.350969628 | 0.725611134 | 0.964157231 |
| 0.663924872 | -0.350914498 | 0.725652494 | 0.964157231 |
| 0.413903608 | -0.350906907 | 0.725658189 | 0.964157231 |
| 1.685671762 | 0.350893115 | 0.725668537 | 0.964157231 |
| 1.569651074 | 0.350888053 | 0.725672335 | 0.964157231 |
| 0.826954625 | -0.350863341 | 0.725690875 | 0.964157231 |
| 2.119049221 | -0.35079396 | 0.725742929 | 0.964163497 |
| 2.757340409 | 0.350769079 | 0.725761596 | 0.964163497 |
| 0.199582621 | 0.350715937 | 0.725801468 | 0.964163497 |
| 0.140015171 | 0.350661038 | 0.725842659 | 0.964163497 |
| 0.182314269 | -0.350622537 | 0.725871547 | 0.964163497 |
| 1.250374397 | -0.350615358 | 0.725876933 | 0.964163497 |
| 2.585941528 | -0.350613067 | 0.725878652 | 0.964163497 |
| 2.674791015 | -0.350604203 | 0.725885303 | 0.964163497 |
| 1.342782974 | -0.350512468 | 0.725954135 | 0.964188127 |
| 0.666398942 | 0.350488989 | 0.725971752 | 0.964188127 |
| 0.150493688 | 0.350412543 | 0.726029114 | 0.964188127 |
| 0.094386099 | 0.350404231 | 0.726035352 | 0.964188127 |
| 2.677658098 | -0.350347574 | 0.726077866 | 0.964188127 |
| 1.588747113 | -0.350344101 | 0.726080472 | 0.964188127 |
| 0.375816924 | 0.35033444 | 0.726087722 | 0.964188127 |
| 1.736969765 | 0.350291361 | 0.726120048 | 0.964188127 |
| 0.273921373 | 0.350264337 | 0.726140327 | 0.964188127 |
| 0.366741 | 0.350257405 | 0.726145529 | 0.964188127 |
| 3.230150156 | -0.350207506 | 0.726182974 | 0.964188127 |
| 0.418531725 | 0.35019456 | 0.726192689 | 0.964188127 |
| 0.129950167 | -0.350168646 | 0.726212136 | 0.964188127 |
| 3.230825922 | -0.350111394 | 0.7262551 | 0.964213684 |
| 0.164313624 | 0.349971399 | 0.726360162 | 0.964240778 |
| 0.122732695 | -0.349914235 | 0.726403063 | 0.964240778 |
| 0.512586943 | 0.349910434 | 0.726405916 | 0.964240778 |
| 0.230863191 | -0.349893642 | 0.726418519 | 0.964240778 |
| 0.348122261 | -0.349851418 | 0.726450208 | 0.964240778 |
| 0.224632733 | -0.34984013 | 0.72645868 | 0.964240778 |
| 2.696032793 | 0.349831727 | 0.726464987 | 0.964240778 |
| 0.550946322 | 0.349831397 | 0.726465234 | 0.964240778 |
| 0.179240667 | 0.349754145 | 0.726523215 | 0.964286256 |
| 0.533570842 | -0.349636349 | 0.726611628 | 0.964372122 |
| 1.639818119 | -0.349554758 | 0.726672869 | 0.96437726 |
| 0.142118608 | 0.349515957 | 0.726701994 | 0.96437726 |
| 1.162912547 | 0.349515428 | 0.726702391 | 0.96437726 |
| 2.106000705 | -0.349485576 | 0.726724798 | 0.96437726 |
| 0.296756547 | 0.349448753 | 0.726752438 | 0.96437726 |

| | | | |
|---|---|---|---|
| 0.557479007 | -0.349426306 | 0.726769287 | 0.96437726 |
| 0.657754543 | -0.349392708 | 0.726794507 | 0.96437726 |
| 1.58581526 | 0.349343477 | 0.726831462 | 0.96437726 |
| 0.53614314 | -0.349284979 | 0.726875374 | 0.96437726 |
| 0.5565787 | -0.349231167 | 0.72691577 | 0.96437726 |
| 0.324836371 | 0.349218362 | 0.726925382 | 0.96437726 |
| 0.30979486 | 0.349191091 | 0.726945854 | 0.96437726 |
| 2.724967614 | -0.349182704 | 0.72695215 | 0.96437726 |
| 0.436664945 | 0.349144665 | 0.726980706 | 0.96437726 |
| 1.649481458 | -0.349143907 | 0.726981275 | 0.96437726 |
| 1.673393884 | 0.349100937 | 0.727013533 | 0.96437726 |
| 1.14399866 | -0.349083834 | 0.727026373 | 0.96437726 |
| 0.200173036 | 0.349062424 | 0.727042446 | 0.96437726 |
| 1.048113162 | 0.348957481 | 0.727121231 | 0.964435671 |
| 3.228066501 | 0.348940574 | 0.727133924 | 0.964435671 |
| 0.424605588 | -0.348831157 | 0.727216071 | 0.96448493 |
| 0.266960831 | 0.348822207 | 0.727222791 | 0.96448493 |
| 3.231465386 | 0.348742434 | 0.727282684 | 0.96448493 |
| 0.320721552 | 0.348736779 | 0.72728693 | 0.96448493 |
| 0.354069962 | 0.348703734 | 0.727311741 | 0.96448493 |
| 1.76974508 | 0.348701532 | 0.727313394 | 0.96448493 |
| 0.590565802 | 0.348624368 | 0.727371331 | 0.964507 |
| 3.238170417 | -0.348610427 | 0.727381798 | 0.964507 |
| 1.18414005 | -0.348584582 | 0.727401204 | 0.964507 |
| 0.766645431 | 0.348474225 | 0.727484068 | 0.964585417 |
| 0.227565346 | -0.348386814 | 0.727549704 | 0.964614383 |
| 0.49290787 | -0.34838147 | 0.727553717 | 0.964614383 |
| 0.65571573 | 0.348339285 | 0.727585394 | 0.964614383 |
| 3.233710048 | -0.34831875 | 0.727600814 | 0.964614383 |
| 0.172568358 | -0.348265753 | 0.727640611 | 0.964635689 |
| 0.440934521 | 0.348126469 | 0.727745206 | 0.964735043 |
| 3.239031775 | 0.348067198 | 0.727789718 | 0.964735043 |
| 1.205849756 | 0.348024275 | 0.727821953 | 0.964735043 |
| 0.338187428 | -0.347997116 | 0.727842349 | 0.964735043 |
| 3.240718267 | 0.347983701 | 0.727852424 | 0.964735043 |
| 2.048607307 | 0.34796904 | 0.727863435 | 0.964735043 |
| 0.154013339 | 0.347909533 | 0.727908126 | 0.964735043 |
| 2.089681988 | 0.347908727 | 0.727908731 | 0.964735043 |
| 0.708559645 | 0.347868144 | 0.72793921 | 0.964735043 |
| 0.188754641 | -0.347850002 | 0.727952835 | 0.964735043 |
| 0.354652789 | 0.347771087 | 0.728012105 | 0.964782143 |
| 1.704160871 | 0.347714326 | 0.728054736 | 0.964807193 |
| 0.412385025 | -0.347636417 | 0.728113253 | 0.96485329 |
| 0.481900417 | 0.347520488 | 0.728200329 | 0.964937229 |
| 0.116016858 | -0.347471036 | 0.728237474 | 0.964943283 |

| | | | |
|---|---|---|---|
| 0.346350548 | -0.347419818 | 0.728275947 | 0.964943283 |
| 1.027369418 | 0.347419618 | 0.728276097 | 0.964943283 |
| 2.103873329 | 0.347225063 | 0.728422243 | 0.965039139 |
| 3.23593721 | -0.347220304 | 0.728425818 | 0.965039139 |
| 0.25366081 | 0.34717619 | 0.728458957 | 0.965039139 |
| 0.175349585 | 0.347153513 | 0.728475993 | 0.965039139 |
| 0.484918473 | 0.347137824 | 0.728487778 | 0.965039139 |
| 0.461314597 | -0.347061434 | 0.728545166 | 0.965039139 |
| 2.685818724 | -0.347018983 | 0.728577057 | 0.965039139 |
| 0.271486335 | 0.346982215 | 0.72860468 | 0.965039139 |
| 0.370044518 | -0.346963823 | 0.728618498 | 0.965039139 |
| 1.171293999 | 0.346912155 | 0.728657315 | 0.965039139 |
| 0.08369119 | 0.346893447 | 0.72867137 | 0.965039139 |
| 1.293507276 | 0.346891805 | 0.728672604 | 0.965039139 |
| 3.230694736 | -0.346869032 | 0.728689713 | 0.965039139 |
| 0.239074949 | 0.346853323 | 0.728701515 | 0.965039139 |
| 0.42141675 | 0.346849381 | 0.728704476 | 0.965039139 |
| 0.145835547 | 0.346746452 | 0.728781809 | 0.96509399 |
| 0.3913612 | -0.346700796 | 0.728816112 | 0.96509399 |
| 2.676696952 | -0.346698126 | 0.728818118 | 0.96509399 |
| 2.09194016 | -0.34656242 | 0.728920082 | 0.96509399 |
| 0.286103748 | -0.346536567 | 0.728939508 | 0.96509399 |
| 0.194561464 | 0.346508719 | 0.728960433 | 0.96509399 |
| 3.239547687 | -0.346491149 | 0.728973635 | 0.96509399 |
| 0.251925198 | 0.346488718 | 0.728975461 | 0.96509399 |
| 2.661785073 | 0.346454166 | 0.729001424 | 0.96509399 |
| 3.232554683 | -0.346443646 | 0.729009328 | 0.96509399 |
| 0.21727712 | -0.346441915 | 0.72901063 | 0.96509399 |
| 0.486264628 | 0.346415155 | 0.729030738 | 0.96509399 |
| 0.608198064 | -0.346336124 | 0.729090123 | 0.96512306 |
| 0.060881441 | 0.346308736 | 0.729110704 | 0.96512306 |
| 2.16983807 | 0.346265166 | 0.729143444 | 0.96512306 |
| 2.03668381 | -0.346196119 | 0.729195331 | 0.96512306 |
| 0.626437066 | -0.346194311 | 0.72919669 | 0.96512306 |
| 0.247145246 | -0.346183758 | 0.729204621 | 0.96512306 |
| 0.498148427 | -0.346157968 | 0.729224001 | 0.96512306 |
| 0.335959567 | 0.346133222 | 0.729242597 | 0.96512306 |
| 3.237076213 | -0.346097737 | 0.729269264 | 0.965126936 |
| 0.209391118 | 0.345920997 | 0.729402088 | 0.965267835 |
| 0.406932779 | 0.345888374 | 0.729426606 | 0.965267835 |
| 1.029274576 | 0.345831352 | 0.729469462 | 0.965267835 |
| 2.053056631 | 0.345799105 | 0.729493697 | 0.965267835 |
| 3.231752181 | 0.345798123 | 0.729494436 | 0.965267835 |
| 2.079082556 | -0.345725862 | 0.729548746 | 0.965283519 |
| 2.730447485 | -0.345704825 | 0.729564558 | 0.965283519 |

| | | | |
|---|---|---|---|
| 0.328100693 | 0.345687588 | 0.729577513 | 0.965283519 |
| 2.087842102 | -0.345618537 | 0.729629413 | 0.965320773 |
| 0.128845672 | 0.345483908 | 0.729730606 | 0.965348776 |
| 3.238940692 | 0.345478654 | 0.729734555 | 0.965348776 |
| 0.557394822 | 0.345455826 | 0.729751714 | 0.965348776 |
| 0.69854989 | -0.345438857 | 0.729764469 | 0.965348776 |
| 0.18092155 | -0.345351527 | 0.729830114 | 0.965348776 |
| 1.213828224 | 0.345211883 | 0.729935086 | 0.965348776 |
| 1.087628493 | -0.345123672 | 0.730001398 | 0.965348776 |
| 1.234332041 | -0.345115127 | 0.730007822 | 0.965348776 |
| 1.087126199 | -0.345104622 | 0.730015719 | 0.965348776 |
| 0.397385589 | -0.345103837 | 0.730016309 | 0.965348776 |
| 2.884613468 | 0.345084713 | 0.730030685 | 0.965348776 |
| 3.234861533 | -0.345081791 | 0.730032883 | 0.965348776 |
| 0.265947056 | 0.345070408 | 0.730041439 | 0.965348776 |
| 2.168187879 | -0.345063868 | 0.730046356 | 0.965348776 |
| 1.635733079 | 0.345059054 | 0.730049975 | 0.965348776 |
| 0.381023082 | -0.345053052 | 0.730054488 | 0.965348776 |
| 1.06715218 | 0.345021855 | 0.730077941 | 0.965348776 |
| 0.100813478 | -0.345021835 | 0.730077955 | 0.965348776 |
| 3.237124722 | -0.344958151 | 0.730125832 | 0.965358175 |
| 1.305868726 | 0.344930123 | 0.730146904 | 0.965358175 |
| 0.630827868 | -0.344917634 | 0.730156294 | 0.965358175 |
| 0.358239957 | 0.344859813 | 0.730199764 | 0.965382213 |
| 0.668677436 | -0.34482922 | 0.730222765 | 0.965382213 |
| 2.062027656 | -0.344798704 | 0.730245707 | 0.965382213 |
| 0.137898816 | 0.344748663 | 0.730283331 | 0.965400561 |
| 0.252809607 | -0.344678321 | 0.730336218 | 0.965439085 |
| 3.235564401 | -0.344582084 | 0.730408577 | 0.965480323 |
| 3.232597705 | 0.344573086 | 0.730415343 | 0.965480323 |
| 0.805142725 | 0.34450745 | 0.730464694 | 0.965480323 |
| 0.23821108 | -0.344506783 | 0.730465196 | 0.965480323 |
| 2.669926625 | -0.344469211 | 0.730493447 | 0.965480323 |
| 2.096867475 | -0.344447341 | 0.730509892 | 0.965480323 |
| 0.298534814 | 0.344369318 | 0.73056856 | 0.96550172 |
| 2.728724567 | 0.344325708 | 0.730601353 | 0.96550172 |
| 1.040030073 | 0.344310344 | 0.730612906 | 0.96550172 |
| 0.090684585 | -0.344299489 | 0.730621069 | 0.96550172 |
| 2.148484922 | 0.34421754 | 0.730682693 | 0.965551772 |
| 0.23415183 | -0.344179293 | 0.730711454 | 0.965558397 |
| 0.372910499 | -0.344141439 | 0.73073992 | 0.96556463 |
| 0.125410993 | -0.344086953 | 0.730780895 | 0.965587391 |
| 2.089815124 | -0.343992079 | 0.730852243 | 0.965650283 |
| 0.399502518 | -0.343900042 | 0.73092146 | 0.965655117 |
| 0.414124269 | 0.3438535 | 0.730956463 | 0.965655117 |

| | | | |
|---|---|---|---|
| 1.020159653 | -0.343842695 | 0.730964589 | 0.965655117 |
| 0.620554653 | 0.343830165 | 0.730974013 | 0.965655117 |
| 0.275959511 | 0.343829311 | 0.730974655 | 0.965655117 |
| 0.464339412 | 0.343794669 | 0.731000709 | 0.96565816 |
| 0.275781859 | -0.343718105 | 0.731058294 | 0.965702853 |
| 0.81599228 | -0.343536996 | 0.731194514 | 0.965851415 |
| 1.664716658 | 0.343498699 | 0.731223319 | 0.965858085 |
| 0.207267617 | -0.34337676 | 0.731315041 | 0.965928941 |
| 0.328651766 | -0.343278509 | 0.731388947 | 0.965928941 |
| 1.165437351 | -0.343264216 | 0.731399698 | 0.965928941 |
| 0.59205117 | -0.34321726 | 0.731435021 | 0.965928941 |
| 0.645018749 | -0.34317884 | 0.731463922 | 0.965928941 |
| 0.670841645 | -0.343121844 | 0.731506798 | 0.965928941 |
| 1.669361627 | -0.343103405 | 0.731520669 | 0.965928941 |
| 0.314485009 | -0.343041104 | 0.731567538 | 0.965928941 |
| 3.229801114 | 0.343010788 | 0.731590344 | 0.965928941 |
| 0.191374464 | 0.342977367 | 0.731615487 | 0.965928941 |
| 0.205954534 | 0.342954796 | 0.731632468 | 0.965928941 |
| 1.634558305 | -0.342948772 | 0.731637 | 0.965928941 |
| 1.170169759 | -0.342931623 | 0.731649901 | 0.965928941 |
| 1.567433838 | 0.342908109 | 0.731667591 | 0.965928941 |
| 0.714846036 | -0.34289631 | 0.731676468 | 0.965928941 |
| 2.701325213 | 0.342892149 | 0.731679598 | 0.965928941 |
| 0.258795568 | -0.342890501 | 0.731680838 | 0.965928941 |
| 0.765382416 | -0.34282425 | 0.731730682 | 0.965963377 |
| 1.559011811 | -0.342730221 | 0.731801425 | 0.966025401 |
| 3.233277527 | -0.342555292 | 0.731933041 | 0.96616452 |
| 0.305443276 | 0.342526985 | 0.73195434 | 0.96616452 |
| 0.142493447 | 0.342448533 | 0.73201337 | 0.966180064 |
| 0.703692186 | -0.34244817 | 0.732013643 | 0.966180064 |
| 1.166810792 | 0.342388533 | 0.732058517 | 0.966207927 |
| 0.202469623 | -0.342283715 | 0.732137389 | 0.966239935 |
| 2.749129882 | -0.342233609 | 0.732175094 | 0.966239935 |
| 2.657559929 | 0.342202081 | 0.732198819 | 0.966239935 |
| 0.288049493 | 0.342184686 | 0.73221191 | 0.966239935 |
| 0.495409421 | -0.342167452 | 0.732224878 | 0.966239935 |
| 0.322801086 | -0.342151742 | 0.7322367 | 0.966239935 |
| 0.483830533 | 0.34206169 | 0.732304468 | 0.966239935 |
| 1.701782669 | -0.342024325 | 0.732332587 | 0.966239935 |
| 0.428656606 | 0.341999935 | 0.732350941 | 0.966239935 |
| 0.329477613 | -0.341971543 | 0.732372308 | 0.966239935 |
| 0.556528568 | -0.341941464 | 0.732394945 | 0.966239935 |
| 0.224831223 | 0.341879579 | 0.732441518 | 0.966239935 |
| 0.303254913 | -0.341826727 | 0.732481295 | 0.966239935 |
| 2.647792353 | 0.341795355 | 0.732504905 | 0.966239935 |

| | | | |
|---|---|---|---|
| 0.588905712 | 0.341795212 | 0.732505013 | 0.966239935 |
| 0.192083717 | -0.341759713 | 0.732531731 | 0.966239935 |
| 0.13950593 | -0.34169338 | 0.732581655 | 0.966239935 |
| 0.182447704 | 0.341689687 | 0.732584434 | 0.966239935 |
| 2.0344783 | 0.341662791 | 0.732604678 | 0.966239935 |
| 0.156633267 | -0.34166128 | 0.732605814 | 0.966239935 |
| 0.439262025 | -0.341654337 | 0.73261104 | 0.966239935 |
| 0.77165414 | 0.341630716 | 0.732628819 | 0.966239935 |
| 1.600707286 | 0.341619337 | 0.732637383 | 0.966239935 |
| 0.320241316 | 0.341564932 | 0.732678332 | 0.966239935 |
| 2.642277475 | -0.34149969 | 0.732727438 | 0.966239935 |
| 3.235403124 | 0.341440316 | 0.732772129 | 0.966239935 |
| 0.141971362 | 0.341434316 | 0.732776645 | 0.966239935 |
| 1.117421704 | 0.341416514 | 0.732790044 | 0.966239935 |
| 0.113069125 | 0.341377746 | 0.732819226 | 0.966239935 |
| 0.085678095 | -0.341272623 | 0.732898356 | 0.966239935 |
| 0.383915722 | -0.341263809 | 0.732904991 | 0.966239935 |
| 2.671510658 | -0.341262749 | 0.732905789 | 0.966239935 |
| 2.708230081 | -0.341260206 | 0.732907703 | 0.966239935 |
| 0.7331289 | 0.341233175 | 0.73292805 | 0.966239935 |
| 0.100541594 | -0.341199531 | 0.732953377 | 0.966239935 |
| 0.35334691 | 0.34116461 | 0.732979664 | 0.966239935 |
| 1.028167715 | 0.341157804 | 0.732984787 | 0.966239935 |
| 0.645169266 | 0.341134667 | 0.733002204 | 0.966239935 |
| 1.167222111 | 0.341124835 | 0.733009606 | 0.966239935 |
| 1.098589804 | 0.341062772 | 0.733056327 | 0.966270194 |
| 0.425342984 | 0.341029092 | 0.733081681 | 0.966272287 |
| 1.06151191 | -0.340921168 | 0.733162929 | 0.966304683 |
| 0.249469856 | -0.340918607 | 0.733164857 | 0.966304683 |
| 0.242659398 | -0.340894587 | 0.73318294 | 0.966304683 |
| 1.527068985 | -0.340867539 | 0.733203303 | 0.966304683 |
| 0.16440526 | 0.340838598 | 0.733225091 | 0.966304683 |
| 0.074120047 | 0.340745956 | 0.733294839 | 0.966365278 |
| 0.103766347 | 0.340631479 | 0.733381028 | 0.966427638 |
| 1.593806137 | 0.340538278 | 0.733451202 | 0.966427638 |
| 0.239911451 | -0.340529218 | 0.733458024 | 0.966427638 |
| 0.741489941 | -0.340483774 | 0.73349224 | 0.966427638 |
| 1.623750366 | 0.340468213 | 0.733503957 | 0.966427638 |
| 0.372277205 | -0.340441918 | 0.733523756 | 0.966427638 |
| 0.43607811 | -0.340426496 | 0.733535368 | 0.966427638 |
| 1.549620759 | 0.340371735 | 0.733576601 | 0.966427638 |
| 2.708202456 | -0.340249834 | 0.733668392 | 0.966427638 |
| 0.629873536 | 0.340224678 | 0.733687335 | 0.966427638 |
| 1.607022312 | -0.340222553 | 0.733688935 | 0.966427638 |
| 0.368759761 | 0.340176707 | 0.733723459 | 0.966427638 |

| | | | |
|---|---|---|---|
| 0.693805353 | 0.340120718 | 0.73376562 | 0.966427638 |
| 0.386299287 | -0.340052062 | 0.733817322 | 0.966427638 |
| 0.70256107 | -0.340034273 | 0.733830718 | 0.966427638 |
| 0.244945154 | -0.340011418 | 0.73384793 | 0.966427638 |
| 0.30581 | -0.340001222 | 0.733855608 | 0.966427638 |
| 2.121643819 | 0.339955075 | 0.73389036 | 0.966427638 |
| 0.20643157 | 0.339942152 | 0.733900092 | 0.966427638 |
| 0.776872708 | -0.339901383 | 0.733930795 | 0.966427638 |
| 0.155151475 | -0.339875932 | 0.733949962 | 0.966427638 |
| 1.645991626 | 0.339873116 | 0.733952083 | 0.966427638 |
| 0.418287837 | -0.339859926 | 0.733962016 | 0.966427638 |
| 0.319624739 | -0.339852237 | 0.733967807 | 0.966427638 |
| 3.231467336 | -0.339846555 | 0.733972087 | 0.966427638 |
| 0.419083967 | -0.339710036 | 0.734074903 | 0.966427638 |
| 2.672577897 | 0.339694651 | 0.734086491 | 0.966427638 |
| 1.608215805 | -0.339664309 | 0.734109342 | 0.966427638 |
| 2.664861918 | -0.339663492 | 0.734109958 | 0.966427638 |
| 0.472916535 | 0.339621596 | 0.734141513 | 0.966427638 |
| 2.722778419 | 0.33961494 | 0.734146526 | 0.966427638 |
| 0.192478638 | -0.339591378 | 0.734164272 | 0.966427638 |
| 2.103529268 | 0.339573723 | 0.73417757 | 0.966427638 |
| 0.742250813 | -0.339564742 | 0.734184334 | 0.966427638 |
| 1.680480737 | 0.339548162 | 0.734196821 | 0.966427638 |
| 2.096380836 | -0.339546774 | 0.734197867 | 0.966427638 |
| 0.242980585 | 0.339490849 | 0.734239989 | 0.966451795 |
| 0.454843242 | -0.339320864 | 0.734368027 | 0.966561597 |
| 2.146578684 | 0.339245973 | 0.734424439 | 0.966561597 |
| 0.235926715 | 0.339224384 | 0.734440701 | 0.966561597 |
| 0.20300182 | 0.339208648 | 0.734452555 | 0.966561597 |
| 0.337259286 | -0.339183322 | 0.734471632 | 0.966561597 |
| 1.125748238 | 0.339177714 | 0.734475857 | 0.966561597 |
| 0.079254609 | -0.339159178 | 0.73448982 | 0.966561597 |
| 0.667425978 | 0.339119158 | 0.734519967 | 0.966565628 |
| 0.691982275 | 0.339091994 | 0.73454043 | 0.966565628 |
| 0.546030727 | -0.339040741 | 0.734579039 | 0.966585151 |
| 0.473355837 | 0.3389375 | 0.734656814 | 0.966590882 |
| 0.257973899 | -0.338920471 | 0.734669642 | 0.966590882 |
| 1.20161868 | 0.338900349 | 0.734684801 | 0.966590882 |
| 0.535569197 | 0.338826389 | 0.734740521 | 0.966590882 |
| 0.211085736 | -0.338823403 | 0.73474277 | 0.966590882 |
| 0.629647872 | 0.338822914 | 0.734743138 | 0.966590882 |
| 0.466946666 | 0.338763716 | 0.734787737 | 0.966590882 |
| 0.44479298 | -0.338653861 | 0.734870502 | 0.966590882 |
| 0.189363076 | -0.338616829 | 0.734898403 | 0.966590882 |
| 0.40878732 | 0.338553307 | 0.734946263 | 0.966590882 |

| | | | |
|---|---|---|---|
| 0.173419227 | -0.338508764 | 0.734979824 | 0.966590882 |
| 1.722799598 | -0.33849695 | 0.734988725 | 0.966590882 |
| 0.445666894 | 0.338491009 | 0.734993201 | 0.966590882 |
| 1.206006106 | -0.338480984 | 0.735000755 | 0.966590882 |
| 0.192855831 | -0.338463667 | 0.735013803 | 0.966590882 |
| 1.579528735 | -0.338405962 | 0.735057282 | 0.966590882 |
| 2.656632679 | 0.338396953 | 0.73506407 | 0.966590882 |
| 0.180237987 | 0.338358429 | 0.735093098 | 0.966590882 |
| 0.18190634 | -0.338316707 | 0.735124535 | 0.966590882 |
| 0.535643699 | -0.338316246 | 0.735124883 | 0.966590882 |
| 0.345868634 | 0.338309223 | 0.735130174 | 0.966590882 |
| 2.654687554 | -0.33830679 | 0.735132007 | 0.966590882 |
| 0.124904595 | -0.338266615 | 0.73516228 | 0.966590882 |
| 0.535270756 | 0.338222103 | 0.73519582 | 0.966590882 |
| 0.376060787 | -0.338214411 | 0.735201616 | 0.966590882 |
| 0.131054459 | -0.338189893 | 0.735220092 | 0.966590882 |
| 2.143713322 | -0.33816697 | 0.735237365 | 0.966590882 |
| 2.682955532 | -0.33809551 | 0.735291214 | 0.966590882 |
| 2.147543449 | -0.338093948 | 0.735292391 | 0.966590882 |
| 0.552611932 | 0.338088356 | 0.735296605 | 0.966590882 |
| 0.111536393 | 0.33804448 | 0.735329669 | 0.966603093 |
| 0.129165901 | 0.337908154 | 0.735432403 | 0.966706884 |
| 0.332660046 | 0.337842358 | 0.735481988 | 0.966740807 |
| 0.305106875 | 0.337810069 | 0.735506322 | 0.966741539 |
| 3.236010012 | -0.337533944 | 0.735714428 | 0.966821171 |
| 2.076554967 | -0.337485568 | 0.73575089 | 0.966821171 |
| 3.241546698 | 0.337445925 | 0.73578077 | 0.966821171 |
| 1.05224117 | 0.337435101 | 0.735788928 | 0.966821171 |
| 0.454081932 | 0.337427663 | 0.735794534 | 0.966821171 |
| 2.684252366 | 0.33739859 | 0.735816447 | 0.966821171 |
| 2.631520465 | -0.337375163 | 0.735834105 | 0.966821171 |
| 2.131491742 | 0.337361774 | 0.735844197 | 0.966821171 |
| 3.237687533 | -0.337354736 | 0.735849502 | 0.966821171 |
| 0.347070221 | -0.337335487 | 0.735864011 | 0.966821171 |
| 1.511158896 | -0.337331746 | 0.735866831 | 0.966821171 |
| 0.330842254 | -0.337303977 | 0.735887762 | 0.966821171 |
| 0.124556687 | 0.337270546 | 0.735912961 | 0.966821171 |
| 3.238034394 | -0.337258976 | 0.735921682 | 0.966821171 |
| 1.116764435 | 0.337227818 | 0.735945169 | 0.966821171 |
| 0.391185929 | -0.337224889 | 0.735947376 | 0.966821171 |
| 1.700953497 | 0.337129651 | 0.736019166 | 0.966884241 |
| 3.240448178 | -0.337060516 | 0.736071281 | 0.966901108 |
| 0.728885179 | 0.336997872 | 0.736118504 | 0.966901108 |
| 0.187432267 | -0.336993085 | 0.736122113 | 0.966901108 |
| 0.143236995 | 0.336976197 | 0.736134844 | 0.966901108 |

| | | | |
|---|---|---|---|
| 0.412357811 | -0.336954882 | 0.736150912 | 0.966901108 |
| 0.187955707 | 0.336864745 | 0.736218863 | 0.966927235 |
| 0.253727191 | -0.336864119 | 0.736219335 | 0.966927235 |
| 0.612506374 | -0.336817721 | 0.736254314 | 0.966927235 |
| 0.46722029 | -0.336799971 | 0.736267695 | 0.966927235 |
| 0.156452219 | -0.336770764 | 0.736289714 | 0.966927235 |
| 0.139738465 | -0.336709026 | 0.736336258 | 0.966944793 |
| 1.199532881 | 0.336639448 | 0.736388715 | 0.966944793 |
| 3.23543617 | -0.336607104 | 0.7364131 | 0.966944793 |
| 1.650739351 | 0.336566554 | 0.736443672 | 0.966944793 |
| 0.344343264 | -0.336503389 | 0.736491297 | 0.966944793 |
| 0.743509967 | 0.336503382 | 0.736491301 | 0.966944793 |
| 0.385494938 | -0.336469253 | 0.736517034 | 0.966944793 |
| 2.682075503 | 0.336449668 | 0.736531801 | 0.966944793 |
| 2.095060542 | 0.336435478 | 0.7365425 | 0.966944793 |
| 0.286423303 | -0.33643518 | 0.736542724 | 0.966944793 |
| 0.98119528 | -0.336339703 | 0.736614713 | 0.966944793 |
| 0.335085865 | -0.336323857 | 0.736626661 | 0.966944793 |
| 1.392513406 | -0.33631382 | 0.736634229 | 0.966944793 |
| 1.134390875 | -0.336311422 | 0.736636038 | 0.966944793 |
| 0.155351043 | -0.336214483 | 0.736709132 | 0.966990284 |
| 2.776863409 | 0.33617451 | 0.736739274 | 0.966990284 |
| 0.665812495 | 0.336170836 | 0.736742044 | 0.966990284 |
| 0.413232291 | 0.336043328 | 0.736838194 | 0.967085263 |
| 0.411391501 | -0.336001865 | 0.73686946 | 0.967095081 |
| 1.423568045 | 0.335954345 | 0.736905295 | 0.967110893 |
| 1.42439908 | 0.335870505 | 0.73696852 | 0.96716265 |
| 0.319806808 | 0.335685392 | 0.737108123 | 0.967237512 |
| 2.625045156 | -0.335661071 | 0.737126465 | 0.967237512 |
| 2.676136131 | 0.335644976 | 0.737138604 | 0.967237512 |
| 0.555140754 | -0.335632168 | 0.737148263 | 0.967237512 |
| 0.609707267 | 0.335612324 | 0.737163229 | 0.967237512 |
| 0.402426423 | 0.3356056 | 0.737168301 | 0.967237512 |
| 0.341681879 | -0.335451551 | 0.737284486 | 0.967358741 |
| 0.489746631 | -0.335292305 | 0.737404598 | 0.967410292 |
| 0.089837823 | -0.335291602 | 0.737405128 | 0.967410292 |
| 0.310028541 | 0.335215999 | 0.737462154 | 0.967410292 |
| 0.291605195 | 0.33520338 | 0.737471672 | 0.967410292 |
| 1.614700932 | 0.33516099 | 0.737503648 | 0.967410292 |
| 2.054349457 | 0.335157154 | 0.737506541 | 0.967410292 |
| 0.904921214 | 0.335134892 | 0.737523334 | 0.967410292 |
| 2.670978241 | -0.335061667 | 0.737578569 | 0.967410292 |
| 2.714652244 | -0.335048356 | 0.737588609 | 0.967410292 |
| 0.751300988 | -0.335029771 | 0.737602629 | 0.967410292 |
| 1.111193334 | -0.334929009 | 0.737678638 | 0.967410292 |

| | | | |
|---|---|---|---|
| 0.227268316 | -0.33492687 | 0.737680252 | 0.967410292 |
| 0.110730329 | -0.334911377 | 0.737691939 | 0.967410292 |
| 1.091494688 | -0.334871659 | 0.737721902 | 0.967410292 |
| 0.810782393 | -0.334856877 | 0.737733053 | 0.967410292 |
| 0.514492262 | 0.334855922 | 0.737733773 | 0.967410292 |
| 1.191708464 | -0.334837689 | 0.737747528 | 0.967410292 |
| 0.445726526 | -0.334831673 | 0.737752066 | 0.967410292 |
| 1.158483545 | 0.334766978 | 0.737800872 | 0.967424531 |
| 3.241346307 | 0.334754199 | 0.737810513 | 0.967424531 |
| 2.133476507 | 0.334713423 | 0.737841275 | 0.967428674 |
| 0.727178421 | -0.33468693 | 0.737861262 | 0.967428674 |
| 0.476342501 | -0.334588758 | 0.737935326 | 0.967455067 |
| 0.670296075 | 0.334573595 | 0.737946767 | 0.967455067 |
| 0.946718984 | 0.334565629 | 0.737952776 | 0.967455067 |
| 3.227707253 | -0.334496198 | 0.73800516 | 0.967492545 |
| 2.064789396 | 0.33437302 | 0.738098096 | 0.967552821 |
| 0.116424297 | 0.334344654 | 0.738119498 | 0.967552821 |
| 0.115279717 | -0.33433069 | 0.738130034 | 0.967552821 |
| 1.67473107 | -0.334288096 | 0.738162173 | 0.967552821 |
| 0.172162715 | 0.334229347 | 0.7382065 | 0.967552821 |
| 0.820148882 | 0.334212397 | 0.73821929 | 0.967552821 |
| 0.168597074 | 0.334192112 | 0.738234596 | 0.967552821 |
| 0.158324307 | 0.334182939 | 0.738241517 | 0.967552821 |
| 1.260643476 | -0.334125987 | 0.738284491 | 0.967577953 |
| 0.631390085 | 0.334041102 | 0.738348544 | 0.967600289 |
| 0.625341233 | 0.334040323 | 0.738349131 | 0.967600289 |
| 0.534402428 | 0.333894173 | 0.738459417 | 0.967654071 |
| 0.380327903 | -0.33389133 | 0.738461562 | 0.967654071 |
| 0.255556922 | -0.333852292 | 0.738491022 | 0.967654071 |
| 3.235276741 | -0.333828551 | 0.738508937 | 0.967654071 |
| 1.57169361 | 0.333827829 | 0.738509482 | 0.967654071 |
| 1.165006527 | 0.333796705 | 0.73853297 | 0.967654071 |
| 0.536768228 | 0.333688389 | 0.738614712 | 0.967729988 |
| 0.781704941 | 0.333596305 | 0.738684207 | 0.967789852 |
| 0.098314101 | 0.333526178 | 0.738737132 | 0.967828006 |
| 0.514118115 | 0.33348167 | 0.738770724 | 0.967835904 |
| 1.641931156 | -0.333448035 | 0.738796109 | 0.967835904 |
| 0.115206649 | 0.333423569 | 0.738814574 | 0.967835904 |
| 2.086081138 | -0.333346034 | 0.738873094 | 0.967849977 |
| 0.197251064 | 0.333337636 | 0.738879433 | 0.967849977 |
| 1.739827708 | 0.333306628 | 0.738902837 | 0.967849977 |
| 0.39338564 | 0.333278404 | 0.73892414 | 0.967849977 |
| 0.724248957 | -0.33325164 | 0.738944341 | 0.967849977 |
| 1.156217586 | -0.33306235 | 0.739087218 | 0.967969386 |
| 2.65883396 | 0.33291989 | 0.739194755 | 0.967969386 |

| | | | |
| --- | --- | --- | --- |
| 0.165355093 | -0.332897937 | 0.739211327 | 0.967969386 |
| 0.512302751 | 0.332833328 | 0.739260099 | 0.967969386 |
| 0.311607105 | 0.332831588 | 0.739261413 | 0.967969386 |
| 3.238931939 | 0.332814258 | 0.739274495 | 0.967969386 |
| 3.232087968 | -0.33272442 | 0.739342314 | 0.967969386 |
| 1.663915252 | -0.332675865 | 0.73937897 | 0.967969386 |
| 2.769224425 | 0.332659148 | 0.73939159 | 0.967969386 |
| 2.102767307 | 0.332644178 | 0.739402891 | 0.967969386 |
| 0.189001938 | -0.332639568 | 0.739406372 | 0.967969386 |
| 3.231271308 | 0.33257194 | 0.739457427 | 0.967969386 |
| 0.144444166 | 0.332533768 | 0.739486246 | 0.967969386 |
| 0.759059828 | 0.332513182 | 0.739501788 | 0.967969386 |
| 0.631958078 | -0.332409295 | 0.739580221 | 0.967969386 |
| 1.177380581 | 0.332383187 | 0.739599932 | 0.967969386 |
| 1.655451616 | 0.332367733 | 0.7396116 | 0.967969386 |
| 1.684127206 | 0.332318279 | 0.739648938 | 0.967969386 |
| 0.220754744 | 0.332312181 | 0.739653543 | 0.967969386 |
| 0.604049326 | 0.332261402 | 0.739691882 | 0.967969386 |
| 0.829722748 | 0.332241527 | 0.739706889 | 0.967969386 |
| 1.218939915 | 0.332233969 | 0.739712596 | 0.967969386 |
| 3.227875894 | -0.33222929 | 0.739716129 | 0.967969386 |
| 0.656703324 | -0.332224573 | 0.73971969 | 0.967969386 |
| 2.723832692 | -0.332189871 | 0.739745892 | 0.967969386 |
| 0.172657331 | 0.332136166 | 0.739786442 | 0.967969386 |
| 0.174510477 | -0.332108204 | 0.739807556 | 0.967969386 |
| 1.656972585 | 0.332103539 | 0.739811078 | 0.967969386 |
| 1.620254047 | 0.332101285 | 0.73981278 | 0.967969386 |
| 3.234988845 | 0.332047985 | 0.739853026 | 0.967969386 |
| 0.457878598 | -0.332047113 | 0.739853684 | 0.967969386 |
| 2.663231998 | 0.33200364 | 0.73988651 | 0.967969386 |
| 0.369264353 | 0.331971253 | 0.739910966 | 0.967969386 |
| 1.568139759 | -0.331935521 | 0.739937948 | 0.967969386 |
| 0.220408878 | -0.331894945 | 0.739968588 | 0.967969386 |
| 2.057801338 | 0.331886964 | 0.739974614 | 0.967969386 |
| 1.159752669 | 0.331882942 | 0.739977651 | 0.967969386 |
| 0.393270236 | 0.331778656 | 0.740056402 | 0.967969386 |
| 0.32167185 | -0.331774372 | 0.740059638 | 0.967969386 |
| 0.633757298 | 0.331758533 | 0.740071599 | 0.967969386 |
| 3.229807558 | -0.331731246 | 0.740092204 | 0.967969386 |
| 0.446608274 | 0.331684677 | 0.740127372 | 0.967969386 |
| 1.067109955 | -0.331640886 | 0.740160442 | 0.967969386 |
| 1.062091176 | -0.331636458 | 0.740163787 | 0.967969386 |
| 0.381997216 | 0.331560068 | 0.740221476 | 0.967969386 |
| 2.068340134 | 0.331497234 | 0.74026893 | 0.967969386 |
| 2.131422865 | 0.331495559 | 0.740270195 | 0.967969386 |

| | | | |
|---|---|---|---|
| 1.544443031 | 0.331467249 | 0.740291576 | 0.967969386 |
| 2.107394893 | 0.33146396 | 0.74029406 | 0.967969386 |
| 0.559472169 | 0.331410163 | 0.740334689 | 0.967969386 |
| 1.163407133 | -0.331315024 | 0.740406544 | 0.967969386 |
| 0.485628323 | 0.331280527 | 0.740432599 | 0.967969386 |
| 0.584580135 | -0.331219374 | 0.740478787 | 0.967969386 |
| 1.2632881 | 0.331182346 | 0.740506754 | 0.967969386 |
| 0.31230342 | 0.331148396 | 0.740532397 | 0.967969386 |
| 1.564808996 | 0.331148355 | 0.740532428 | 0.967969386 |
| 1.012182883 | -0.331139472 | 0.740539137 | 0.967969386 |
| 0.25264115 | 0.331113331 | 0.740558882 | 0.967969386 |
| 0.613137379 | -0.331054455 | 0.740603353 | 0.967969386 |
| 0.329289947 | -0.331040919 | 0.740613578 | 0.967969386 |
| 3.23144226 | 0.331024757 | 0.740625785 | 0.967969386 |
| 0.1519939 | -0.331021548 | 0.740628209 | 0.967969386 |
| 1.0650331 | 0.331016698 | 0.740631872 | 0.967969386 |
| 0.334884938 | 0.331010715 | 0.740636392 | 0.967969386 |
| 1.620093507 | 0.330969516 | 0.740667512 | 0.967969386 |
| 0.135149152 | 0.330965971 | 0.74067019 | 0.967969386 |
| 0.88607782 | 0.330922263 | 0.740703205 | 0.967969386 |
| 0.26068669 | -0.330905097 | 0.740716171 | 0.967969386 |
| 0.25373758 | -0.330895919 | 0.740723104 | 0.967969386 |
| 1.596117769 | -0.33081118 | 0.740787115 | 0.967969386 |
| 0.669345516 | -0.330793363 | 0.740800574 | 0.967969386 |
| 1.100144986 | -0.330725517 | 0.740851826 | 0.967969386 |
| 0.168641936 | -0.330689609 | 0.740878952 | 0.967969386 |
| 1.231506829 | 0.330685134 | 0.740882332 | 0.967969386 |
| 1.073092207 | -0.330610614 | 0.740938628 | 0.967969386 |
| 2.36069331 | 0.330575451 | 0.740965192 | 0.967969386 |
| 1.714161046 | 0.330571051 | 0.740968516 | 0.967969386 |
| 1.124209382 | 0.330545066 | 0.740988146 | 0.967969386 |
| 3.239114263 | 0.330507119 | 0.741016814 | 0.967969386 |
| 0.150432395 | 0.330478569 | 0.741038384 | 0.967969386 |
| 2.66153315 | -0.330353108 | 0.741133169 | 0.967969386 |
| 0.788514491 | 0.330344917 | 0.741139357 | 0.967969386 |
| 0.138482295 | -0.330342793 | 0.741140962 | 0.967969386 |
| 0.600590876 | -0.330321952 | 0.741156708 | 0.967969386 |
| 3.234814746 | 0.330296476 | 0.741175956 | 0.967969386 |
| 0.654553385 | -0.330282262 | 0.741186695 | 0.967969386 |
| 1.594720092 | -0.33023784 | 0.741220257 | 0.967969386 |
| 1.710410241 | -0.33022707 | 0.741228395 | 0.967969386 |
| 0.381368029 | -0.330188496 | 0.741257539 | 0.967969386 |
| 2.070736214 | -0.330188259 | 0.741257718 | 0.967969386 |
| 0.639612903 | -0.330188094 | 0.741257842 | 0.967969386 |
| 1.657703659 | 0.330132821 | 0.741299605 | 0.967969386 |

| | | | |
|---|---|---|---|
| 2.098814932 | 0.330118209 | 0.741310645 | 0.967969386 |
| 0.811177936 | 0.330104085 | 0.741321317 | 0.967969386 |
| 0.079338774 | 0.330000568 | 0.741399533 | 0.967969386 |
| 0.191485853 | 0.329979128 | 0.741415733 | 0.967969386 |
| 0.141661869 | -0.329957503 | 0.741432073 | 0.967969386 |
| 0.127084223 | 0.329956926 | 0.741432509 | 0.967969386 |
| 0.650221243 | 0.329927818 | 0.741454504 | 0.967969386 |
| 0.252665425 | -0.329890624 | 0.741482609 | 0.967969386 |
| 0.659500789 | -0.329885534 | 0.741486454 | 0.967969386 |
| 0.738055608 | -0.329853924 | 0.74151034 | 0.967969386 |
| 0.109578961 | -0.329759866 | 0.741581415 | 0.967969386 |
| 0.237033485 | 0.329748786 | 0.741589788 | 0.967969386 |
| 0.648345783 | 0.32972549 | 0.741607392 | 0.967969386 |
| 0.686339903 | -0.329724442 | 0.741608184 | 0.967969386 |
| 0.204635436 | -0.329675672 | 0.741645038 | 0.967969386 |
| 1.620641877 | 0.329665844 | 0.741652465 | 0.967969386 |
| 3.231970124 | 0.329625366 | 0.741683053 | 0.967969386 |
| 0.649973607 | -0.329621077 | 0.741686295 | 0.967969386 |
| 0.412687255 | -0.329568255 | 0.741726212 | 0.967969386 |
| 1.091821 | 0.329510955 | 0.741769515 | 0.967969386 |
| 2.66938076 | -0.32946988 | 0.741800557 | 0.967969386 |
| 1.441864618 | 0.329466168 | 0.741803362 | 0.967969386 |
| 2.12817913 | 0.329386094 | 0.741863877 | 0.967969386 |
| 0.271441778 | 0.329366287 | 0.741878847 | 0.967969386 |
| 0.458122193 | 0.329336958 | 0.741901012 | 0.967969386 |
| 0.285301263 | -0.329319963 | 0.741913857 | 0.967969386 |
| 0.376394864 | -0.329315345 | 0.741917347 | 0.967969386 |
| 1.441974515 | -0.329304595 | 0.741925471 | 0.967969386 |
| 2.674987547 | 0.329290202 | 0.741936349 | 0.967969386 |
| 0.310339101 | 0.329285325 | 0.741940035 | 0.967969386 |
| 0.289614287 | 0.329250752 | 0.741966165 | 0.967972416 |
| 0.346399754 | 0.329080746 | 0.742094657 | 0.968094785 |
| 1.679017441 | -0.329033486 | 0.742130378 | 0.968094785 |
| 1.250857023 | -0.328976819 | 0.74217321 | 0.968094785 |
| 2.074312161 | 0.328967773 | 0.742180047 | 0.968094785 |
| 1.676840731 | 0.328940771 | 0.742200457 | 0.968094785 |
| 0.176331512 | 0.328937635 | 0.742202827 | 0.968094785 |
| 3.233801402 | 0.328905083 | 0.742227432 | 0.968095822 |
| 2.076040311 | -0.328871782 | 0.742252604 | 0.968097596 |
| 3.240447022 | 0.328804233 | 0.742303664 | 0.968104855 |
| 0.392253458 | -0.32878944 | 0.742314846 | 0.968104855 |
| 0.159747024 | -0.328769918 | 0.742329602 | 0.968104855 |
| 3.234425931 | 0.328727302 | 0.742361816 | 0.968115814 |
| 0.502428061 | -0.32861095 | 0.74244977 | 0.968143016 |
| 0.117684643 | 0.328603144 | 0.742455672 | 0.968143016 |

| | | | |
| --- | --- | --- | --- |
| 0.245408029 | 0.32853679 | 0.742505832 | 0.968143016 |
| 0.089143037 | -0.328510753 | 0.742525515 | 0.968143016 |
| 3.236306899 | 0.328498433 | 0.742534829 | 0.968143016 |
| 1.548151709 | -0.32846378 | 0.742561026 | 0.968143016 |
| 0.594993804 | -0.32845635 | 0.742566643 | 0.968143016 |
| 0.213500473 | 0.328447716 | 0.74257317 | 0.968143016 |
| 1.008142736 | -0.328380439 | 0.742624031 | 0.96817828 |
| 1.635629424 | -0.328298853 | 0.742685711 | 0.968227648 |
| 1.563847802 | -0.328192926 | 0.742765796 | 0.968289188 |
| 0.298344546 | -0.328153136 | 0.742795879 | 0.968289188 |
| 1.150206345 | -0.328113086 | 0.74282616 | 0.968289188 |
| 1.120781256 | -0.328053922 | 0.742870893 | 0.968289188 |
| 0.415650853 | -0.328027076 | 0.74289119 | 0.968289188 |
| 0.364338627 | 0.327988317 | 0.742920496 | 0.968289188 |
| 0.247332605 | -0.327971722 | 0.742933043 | 0.968289188 |
| 0.251717287 | 0.327953185 | 0.742947059 | 0.968289188 |
| 1.087137569 | -0.327952926 | 0.742947256 | 0.968289188 |
| 0.435284876 | -0.327849452 | 0.743025495 | 0.968312077 |
| 0.312521874 | -0.327831975 | 0.74303871 | 0.968312077 |
| 1.004817474 | -0.327809023 | 0.743056065 | 0.968312077 |
| 1.710262525 | -0.327786624 | 0.743073001 | 0.968312077 |
| 2.711400085 | -0.327772214 | 0.743083898 | 0.968312077 |
| 0.725163691 | -0.32768224 | 0.743151933 | 0.968367347 |
| 0.575628669 | -0.327653128 | 0.743173947 | 0.968367347 |
| 0.308404283 | -0.327604334 | 0.743210844 | 0.96838439 |
| 2.67997473 | 0.327540131 | 0.743259396 | 0.968416616 |
| 1.081091709 | 0.327505177 | 0.743285828 | 0.968420022 |
| 0.094495398 | 0.327450569 | 0.743327124 | 0.968434879 |
| 1.156121614 | -0.327423495 | 0.743347598 | 0.968434879 |
| 0.289893741 | -0.327395608 | 0.743368688 | 0.968434879 |
| 0.475324839 | 0.327291561 | 0.743447375 | 0.96843815 |
| 3.231173441 | -0.327284915 | 0.743452401 | 0.96843815 |
| 3.228180555 | -0.327281286 | 0.743455145 | 0.96843815 |
| 0.25585867 | 0.327227449 | 0.743495862 | 0.96843815 |
| 1.174336275 | 0.327222066 | 0.743499933 | 0.96843815 |
| 0.925828877 | 0.32718396 | 0.743528752 | 0.96843815 |
| 0.527019653 | -0.327171821 | 0.743537933 | 0.96843815 |
| 0.170391017 | 0.327069531 | 0.743615296 | 0.968507887 |
| 0.133987869 | -0.326994997 | 0.743671669 | 0.968550283 |
| 1.247244702 | 0.326929111 | 0.743721503 | 0.968584159 |
| 0.151627807 | 0.326820919 | 0.743803336 | 0.968659707 |
| 1.730771974 | -0.32671055 | 0.74388682 | 0.968698759 |
| 0.154900975 | 0.326679527 | 0.743910287 | 0.968698759 |
| 0.439855089 | 0.32666851 | 0.74391862 | 0.968698759 |
| 0.369570444 | 0.326639668 | 0.743940437 | 0.968698759 |

| | | | |
|---|---|---|---|
| 2.092907057 | -0.326623786 | 0.743952451 | 0.968698759 |
| 0.856806236 | 0.326499007 | 0.744046841 | 0.968790638 |
| 1.038154208 | -0.326426187 | 0.744101927 | 0.968831337 |
| 3.235698264 | -0.32633303 | 0.7441724 | 0.968869397 |
| 0.390691311 | -0.326324546 | 0.744178818 | 0.968869397 |
| 0.227243479 | 0.326230174 | 0.744250214 | 0.968931322 |
| 2.70355929 | -0.326127608 | 0.74432781 | 0.969001316 |
| 3.228153149 | -0.325992696 | 0.744429881 | 0.96905476 |
| 0.198252552 | -0.325956819 | 0.744457026 | 0.96905476 |
| 0.753190985 | -0.325931479 | 0.744476198 | 0.96905476 |
| 0.439140979 | -0.325863386 | 0.744527719 | 0.96905476 |
| 0.064433849 | -0.32584583 | 0.744541002 | 0.96905476 |
| 0.699492798 | -0.325832481 | 0.744551102 | 0.96905476 |
| 0.345547982 | -0.325822144 | 0.744558923 | 0.96905476 |
| 2.758792354 | -0.325821334 | 0.744559537 | 0.96905476 |
| 3.235841085 | 0.325771928 | 0.744596919 | 0.969062806 |
| 0.903630347 | 0.325727216 | 0.744630751 | 0.969062806 |
| 0.337923171 | -0.325718664 | 0.744637222 | 0.969062806 |
| 0.102019026 | 0.325606955 | 0.744721749 | 0.969141788 |
| 0.144419603 | -0.325472457 | 0.744823525 | 0.969210888 |
| 0.247281655 | -0.325454373 | 0.74483721 | 0.969210888 |
| 2.693716263 | -0.325431662 | 0.744854396 | 0.969210888 |
| 0.301844176 | 0.325410777 | 0.7448702 | 0.969210888 |
| 0.261878636 | -0.325327547 | 0.744933185 | 0.969261822 |
| 1.898209596 | 0.325291888 | 0.74496017 | 0.969265915 |
| 0.255428379 | 0.325237059 | 0.745001663 | 0.969276869 |
| 0.217227508 | -0.325166632 | 0.745054961 | 0.969276869 |
| 0.383745219 | 0.325141344 | 0.7450741 | 0.969276869 |
| 0.225592344 | 0.325124696 | 0.745086699 | 0.969276869 |
| 3.24048195 | 0.325054044 | 0.74514017 | 0.969276869 |
| 3.24048195 | 0.325054044 | 0.74514017 | 0.969276869 |
| 1.147698692 | 0.325032574 | 0.745156419 | 0.969276869 |
| 2.686659185 | 0.325028758 | 0.745159306 | 0.969276869 |
| 2.09031494 | -0.324952007 | 0.745217395 | 0.969299326 |
| 1.204349512 | -0.324864011 | 0.745283996 | 0.969299326 |
| 0.263783908 | 0.324821588 | 0.745316105 | 0.969299326 |
| 0.767959754 | 0.324791763 | 0.745338679 | 0.969299326 |
| 2.707396259 | 0.324755102 | 0.745366428 | 0.969299326 |
| 1.659114516 | -0.324715583 | 0.745396339 | 0.969299326 |
| 1.01502622 | -0.324714197 | 0.745397389 | 0.969299326 |
| 1.052811373 | -0.324672431 | 0.745429002 | 0.969299326 |
| 0.279812636 | -0.324659855 | 0.745438521 | 0.969299326 |
| 0.473614965 | -0.324604719 | 0.745480255 | 0.969299326 |
| 1.630969306 | -0.324572067 | 0.745504971 | 0.969299326 |
| 0.490118705 | -0.324547804 | 0.745523336 | 0.969299326 |

| | | | |
| --- | --- | --- | --- |
| 2.790303898 | 0.324541235 | 0.745528309 | 0.969299326 |
| 0.197167888 | 0.324507649 | 0.745553733 | 0.969299326 |
| 0.421905573 | -0.324487427 | 0.745569039 | 0.969299326 |
| 3.233727753 | -0.324482638 | 0.745572664 | 0.969299326 |
| 1.193990344 | 0.324470495 | 0.745581857 | 0.969299326 |
| 1.697071889 | -0.324411156 | 0.745626775 | 0.969326727 |
| 0.454665726 | 0.324360649 | 0.745665008 | 0.969345438 |
| 0.413057701 | -0.324203749 | 0.745783784 | 0.969368107 |
| 0.19443758 | 0.324171848 | 0.745807934 | 0.969368107 |
| 0.443572227 | -0.324068095 | 0.745886481 | 0.969368107 |
| 0.161464579 | -0.324040434 | 0.745907423 | 0.969368107 |
| 0.261947643 | 0.324012357 | 0.745928679 | 0.969368107 |
| 0.601959136 | 0.323998491 | 0.745939177 | 0.969368107 |
| 3.227348107 | 0.323991502 | 0.745944468 | 0.969368107 |
| 1.175321659 | 0.32399052 | 0.745945211 | 0.969368107 |
| 0.28197343 | 0.323956514 | 0.745970957 | 0.969368107 |
| 2.12636783 | 0.323949019 | 0.745976632 | 0.969368107 |
| 2.684307822 | -0.323892177 | 0.746019667 | 0.969368107 |
| 0.41749943 | 0.323881714 | 0.746027589 | 0.969368107 |
| 3.240452368 | 0.323744446 | 0.746131519 | 0.969368107 |
| 1.16217438 | -0.323730313 | 0.746142219 | 0.969368107 |
| 0.365199789 | -0.323729067 | 0.746143163 | 0.969368107 |
| 0.139959299 | -0.32371954 | 0.746150376 | 0.969368107 |
| 1.233373261 | -0.323679695 | 0.746180545 | 0.969368107 |
| 0.39734615 | 0.323675429 | 0.746183775 | 0.969368107 |
| 0.409915651 | 0.323653778 | 0.746200168 | 0.969368107 |
| 0.213960228 | -0.323652765 | 0.746200935 | 0.969368107 |
| 0.168933807 | -0.323623279 | 0.746223262 | 0.969368107 |
| 0.416474246 | -0.323620212 | 0.746225584 | 0.969368107 |
| 1.158588038 | -0.323613306 | 0.746230813 | 0.969368107 |
| 0.601934969 | 0.323531473 | 0.746292776 | 0.969397451 |
| 1.106654596 | -0.323520496 | 0.746301088 | 0.969397451 |
| 3.236725469 | 0.323457398 | 0.746348867 | 0.969428542 |
| 0.371718534 | -0.323357097 | 0.746424818 | 0.969460563 |
| 3.229519661 | 0.323330982 | 0.746444593 | 0.969460563 |
| 2.175371535 | -0.323330376 | 0.746445052 | 0.969460563 |
| 0.255089268 | -0.323275446 | 0.746486648 | 0.969480074 |
| 0.119647917 | -0.323245166 | 0.746509578 | 0.969480074 |
| 0.545141183 | 0.323119046 | 0.746605086 | 0.969480074 |
| 2.667563017 | 0.323060957 | 0.746649078 | 0.969480074 |
| 2.105043315 | 0.323057024 | 0.746652056 | 0.969480074 |
| 0.390220858 | -0.323056854 | 0.746652185 | 0.969480074 |
| 0.551669332 | 0.323034124 | 0.746669399 | 0.969480074 |
| 0.183673769 | 0.323030518 | 0.74667213 | 0.969480074 |
| 3.235658675 | -0.323027154 | 0.746674677 | 0.969480074 |

| | | | |
|---|---|---|---|
| 0.139587072 | 0.322891017 | 0.74677778 | 0.9695255 |
| 2.11393355 | -0.32288792 | 0.746780125 | 0.9695255 |
| 0.477055798 | 0.322861486 | 0.746800145 | 0.9695255 |
| 0.287480822 | -0.322823699 | 0.746828764 | 0.9695255 |
| 0.090051577 | -0.322823529 | 0.746828893 | 0.9695255 |
| 0.369089846 | -0.322689832 | 0.746930153 | 0.969578114 |
| 1.642527418 | 0.322666262 | 0.746948006 | 0.969578114 |
| 0.988400366 | -0.322637494 | 0.746969795 | 0.969578114 |
| 2.095219954 | 0.322622428 | 0.746981206 | 0.969578114 |
| 0.168453813 | 0.32255122 | 0.747035141 | 0.969578114 |
| 2.111105675 | 0.322446303 | 0.747114611 | 0.969578114 |
| 2.157571751 | 0.322434813 | 0.747123314 | 0.969578114 |
| 0.096735074 | 0.322410192 | 0.747141964 | 0.969578114 |
| 0.814258873 | -0.322384734 | 0.747161248 | 0.969578114 |
| 1.475463715 | 0.322383286 | 0.747162345 | 0.969578114 |
| 0.167468999 | 0.322337832 | 0.747196776 | 0.969578114 |
| 0.104894185 | -0.322275195 | 0.747244223 | 0.969578114 |
| 2.061815476 | 0.322252489 | 0.747261423 | 0.969578114 |
| 0.302617341 | 0.322215615 | 0.747289356 | 0.969578114 |
| 3.228866228 | 0.322214123 | 0.747290486 | 0.969578114 |
| 0.153619701 | -0.322122816 | 0.747359654 | 0.969578114 |
| 0.144771015 | 0.322086332 | 0.747387293 | 0.969578114 |
| 0.336677952 | -0.322054436 | 0.747411456 | 0.969578114 |
| 1.656579655 | 0.322041498 | 0.747421257 | 0.969578114 |
| 0.300301896 | 0.322022312 | 0.747435791 | 0.969578114 |
| 0.447106686 | 0.322016054 | 0.747440533 | 0.969578114 |
| 1.620746707 | 0.322014732 | 0.747441534 | 0.969578114 |
| 1.674230821 | 0.321978974 | 0.747468623 | 0.969578114 |
| 0.232968784 | 0.321964471 | 0.74747961 | 0.969578114 |
| 1.559325478 | -0.321930647 | 0.747505235 | 0.969578114 |
| 0.594992139 | -0.321913497 | 0.747518228 | 0.969578114 |
| 0.359618515 | 0.321909771 | 0.74752105 | 0.969578114 |
| 0.376933186 | 0.321848295 | 0.747567625 | 0.969578114 |
| 1.593694859 | 0.321846005 | 0.74756936 | 0.969578114 |
| 2.739893628 | 0.321825577 | 0.747584837 | 0.969578114 |
| 1.553520399 | -0.321789721 | 0.747612002 | 0.969582417 |
| 0.603430252 | 0.321634412 | 0.747729671 | 0.969681401 |
| 2.736738152 | 0.321604907 | 0.747752026 | 0.969681401 |
| 1.643337878 | -0.321571688 | 0.747777195 | 0.969681401 |
| 0.179096262 | -0.321563072 | 0.747783724 | 0.969681401 |
| 0.266890429 | -0.32151756 | 0.747818207 | 0.969695189 |
| 0.515721153 | 0.3214383 | 0.747878262 | 0.969719512 |
| 0.623452596 | -0.321406424 | 0.747902416 | 0.969719512 |
| 3.231083504 | 0.321398372 | 0.747908517 | 0.969719512 |
| 0.280552724 | 0.321241386 | 0.748027471 | 0.969771072 |

| | | | |
|---|---|---|---|
| 0.137263663 | -0.321237155 | 0.748030677 | 0.969771072 |
| 0.329266946 | -0.321236737 | 0.748030994 | 0.969771072 |
| 2.704111595 | 0.321219983 | 0.74804369 | 0.969771072 |
| 1.537050215 | -0.321149298 | 0.748097253 | 0.969782995 |
| 3.236349469 | -0.321093268 | 0.748139712 | 0.969782995 |
| 0.428559796 | -0.32108587 | 0.748145318 | 0.969782995 |
| 1.361416384 | 0.321049215 | 0.748173095 | 0.969782995 |
| 0.463948737 | -0.321000824 | 0.748209766 | 0.969782995 |
| 0.349454611 | -0.320925 | 0.748267228 | 0.969782995 |
| 3.234872722 | 0.320874246 | 0.748305691 | 0.969782995 |
| 0.466236956 | -0.320833508 | 0.748336565 | 0.969782995 |
| 1.992139191 | 0.320831667 | 0.74833796 | 0.969782995 |
| 2.794109731 | -0.32082436 | 0.748343498 | 0.969782995 |
| 0.834899658 | 0.320815649 | 0.7483501 | 0.969782995 |
| 0.3287761 | -0.32079788 | 0.748363566 | 0.969782995 |
| 0.34740371 | -0.320757508 | 0.748394163 | 0.969782995 |
| 1.684825828 | -0.320587474 | 0.748523031 | 0.969782995 |
| 2.072494189 | -0.3205826 | 0.748526726 | 0.969782995 |
| 1.045615357 | -0.32056781 | 0.748537935 | 0.969782995 |
| 2.727195042 | 0.320563531 | 0.748541178 | 0.969782995 |
| 0.126164982 | 0.320559692 | 0.748544088 | 0.969782995 |
| 0.073586424 | -0.320548585 | 0.748552506 | 0.969782995 |
| 1.101187807 | 0.320529969 | 0.748566616 | 0.969782995 |
| 0.222553375 | 0.320528467 | 0.748567754 | 0.969782995 |
| 1.144669477 | 0.32051543 | 0.748577636 | 0.969782995 |
| 1.959180689 | -0.320466796 | 0.748614497 | 0.969799847 |
| 0.099496278 | -0.320240804 | 0.748785793 | 0.96997165 |
| 2.700367615 | -0.320228883 | 0.748794829 | 0.96997165 |
| 2.094840238 | -0.320158125 | 0.748848465 | 0.970010224 |
| 2.184344436 | 0.320076258 | 0.748910523 | 0.970059492 |
| 0.465225391 | -0.320045 | 0.748934218 | 0.970059492 |
| 3.236811348 | -0.319922422 | 0.74902714 | 0.970118425 |
| 2.668551643 | -0.319922028 | 0.749027439 | 0.970118425 |
| 3.23487229 | -0.319813412 | 0.74910978 | 0.970194166 |
| 0.211122362 | 0.319770325 | 0.749142444 | 0.970205565 |
| 0.288801695 | 0.319701563 | 0.749194575 | 0.970210096 |
| 0.079843575 | 0.319644247 | 0.749238028 | 0.970210096 |
| 0.34539871 | 0.319642596 | 0.74923928 | 0.970210096 |
| 3.239766962 | -0.319573813 | 0.749291428 | 0.970210096 |
| 1.05696635 | -0.319549996 | 0.749309486 | 0.970210096 |
| 2.650049308 | -0.319485408 | 0.749358455 | 0.970210096 |
| 0.239971151 | -0.31948164 | 0.749361311 | 0.970210096 |
| 3.23606955 | -0.319435926 | 0.749395971 | 0.970210096 |
| 0.363508435 | -0.319433446 | 0.749397852 | 0.970210096 |
| 1.253032425 | -0.319394783 | 0.749427166 | 0.970210096 |

| | | | |
| --- | --- | --- | --- |
| 3.228000791 | 0.319344261 | 0.749465473 | 0.970210096 |
| 0.508604635 | -0.319300768 | 0.74949845 | 0.970210096 |
| 0.593115794 | -0.319230631 | 0.749551631 | 0.970210096 |
| 0.473866585 | -0.319160266 | 0.749604985 | 0.970210096 |
| 0.63763774 | 0.319131443 | 0.749626842 | 0.970210096 |
| 3.230550301 | -0.319109667 | 0.749643353 | 0.970210096 |
| 0.315593953 | 0.319103465 | 0.749648056 | 0.970210096 |
| 0.526565038 | -0.319035378 | 0.749699685 | 0.970210096 |
| 1.137995255 | 0.319030616 | 0.749703297 | 0.970210096 |
| 3.23049922 | 0.319018992 | 0.749712111 | 0.970210096 |
| 0.635455357 | -0.318903954 | 0.749799346 | 0.970210096 |
| 0.377976309 | -0.318812572 | 0.749868645 | 0.970210096 |
| 0.235989891 | -0.318796508 | 0.749880826 | 0.970210096 |
| 1.194988477 | 0.318777563 | 0.749895193 | 0.970210096 |
| 0.822107523 | -0.318706931 | 0.749948758 | 0.970210096 |
| 0.369703138 | -0.318644564 | 0.749996056 | 0.970210096 |
| 0.112488198 | -0.318554516 | 0.750064349 | 0.970210096 |
| 1.61773403 | -0.318445918 | 0.750146712 | 0.970210096 |
| 0.217332443 | 0.318408615 | 0.750175004 | 0.970210096 |
| 0.714786406 | 0.318388319 | 0.750190397 | 0.970210096 |
| 0.303860699 | 0.318379748 | 0.750196898 | 0.970210096 |
| 1.653864007 | -0.318337289 | 0.750229102 | 0.970210096 |
| 0.385552449 | -0.318299127 | 0.750258046 | 0.970210096 |
| 1.591540591 | -0.318223888 | 0.750315114 | 0.970210096 |
| 0.455526174 | -0.318184312 | 0.750345132 | 0.970210096 |
| 1.972670771 | 0.318149562 | 0.75037149 | 0.970210096 |
| 0.222859238 | 0.318137972 | 0.750380281 | 0.970210096 |
| 0.296364333 | 0.318130634 | 0.750385847 | 0.970210096 |
| 0.327201324 | -0.31810525 | 0.750405101 | 0.970210096 |
| 0.317045933 | -0.31798203 | 0.750498568 | 0.970210096 |
| 2.157285638 | 0.31796144 | 0.750514186 | 0.970210096 |
| 0.526947462 | -0.317958213 | 0.750516634 | 0.970210096 |
| 1.113792934 | -0.317927045 | 0.750540278 | 0.970210096 |
| 2.662689228 | -0.317916275 | 0.750548447 | 0.970210096 |
| 0.660991934 | 0.317872557 | 0.75058161 | 0.970210096 |
| 2.031308674 | 0.317865108 | 0.750587261 | 0.970210096 |
| 0.197405265 | -0.317742639 | 0.750680165 | 0.970210096 |
| 0.244383751 | 0.317650419 | 0.750750124 | 0.970210096 |
| 1.640190521 | 0.31763783 | 0.750759675 | 0.970210096 |
| 0.114945968 | -0.317568118 | 0.750812561 | 0.970210096 |
| 3.236340217 | 0.31753584 | 0.750837049 | 0.970210096 |
| 3.24007674 | -0.317462452 | 0.750892726 | 0.970210096 |
| 0.38774449 | -0.317461771 | 0.750893243 | 0.970210096 |
| 1.076472643 | -0.317444309 | 0.750906491 | 0.970210096 |
| 0.161922953 | 0.317438811 | 0.750910662 | 0.970210096 |

| | | | |
|---|---|---|---|
| 2.654337578 | -0.317424381 | 0.75092161 | 0.970210096 |
| 1.26424701 | 0.317354795 | 0.750974404 | 0.970210096 |
| 0.404153335 | 0.317306613 | 0.75101096 | 0.970210096 |
| 1.153986933 | 0.317282014 | 0.751029623 | 0.970210096 |
| 0.908389434 | 0.317248248 | 0.751055242 | 0.970210096 |
| 0.381722799 | -0.317177385 | 0.751109009 | 0.970210096 |
| 0.167205467 | 0.317164946 | 0.751118447 | 0.970210096 |
| 0.412443089 | -0.31711082 | 0.751159515 | 0.970210096 |
| 0.708828368 | -0.317107062 | 0.751162367 | 0.970210096 |
| 0.152846773 | 0.317089274 | 0.751175863 | 0.970210096 |
| 0.303795216 | 0.317071781 | 0.751189137 | 0.970210096 |
| 3.234582971 | -0.317040519 | 0.751212857 | 0.970210096 |
| 0.107512958 | 0.316942916 | 0.751286917 | 0.970210096 |
| 0.21253444 | -0.316931451 | 0.751295617 | 0.970210096 |
| 0.136944379 | 0.316928791 | 0.751297635 | 0.970210096 |
| 2.567080378 | 0.316908192 | 0.751313266 | 0.970210096 |
| 0.720842115 | -0.31690524 | 0.751315506 | 0.970210096 |
| 0.419838292 | 0.316807394 | 0.751389754 | 0.970210096 |
| 0.419838292 | 0.316807394 | 0.751389754 | 0.970210096 |
| 0.419838292 | 0.316807394 | 0.751389754 | 0.970210096 |
| 0.419838292 | 0.316807394 | 0.751389754 | 0.970210096 |
| 0.419838292 | 0.316807394 | 0.751389754 | 0.970210096 |
| 0.494286156 | 0.316762038 | 0.751424171 | 0.970210096 |
| 0.113238107 | -0.316705 | 0.751467455 | 0.970210096 |
| 0.713013847 | -0.316682638 | 0.751484424 | 0.970210096 |
| 0.077204384 | 0.316649102 | 0.751509874 | 0.970210096 |
| 0.263607811 | -0.316643316 | 0.751514264 | 0.970210096 |
| 2.684128252 | -0.316638808 | 0.751517686 | 0.970210096 |
| 0.257596322 | -0.316619381 | 0.751532428 | 0.970210096 |
| 1.565296225 | -0.316595015 | 0.751550919 | 0.970210096 |
| 0.378605498 | 0.316561384 | 0.751576441 | 0.970210096 |
| 1.669055423 | 0.316551354 | 0.751584053 | 0.970210096 |
| 0.353979181 | 0.316499704 | 0.75162325 | 0.970210096 |
| 0.270039518 | 0.316478887 | 0.751639048 | 0.970210096 |
| 0.204282659 | -0.316408748 | 0.751692278 | 0.970210096 |
| 2.698618736 | 0.316390991 | 0.751705754 | 0.970210096 |
| 1.557979952 | -0.316382062 | 0.751712531 | 0.970210096 |
| 1.582716487 | 0.31637131 | 0.751720691 | 0.970210096 |
| 0.06266722 | -0.316363284 | 0.751726782 | 0.970210096 |
| 0.36186696 | -0.316355367 | 0.75173279 | 0.970210096 |
| 0.227212859 | 0.316314137 | 0.751764082 | 0.970210096 |
| 0.193194834 | 0.316288102 | 0.751783841 | 0.970210096 |
| 0.156880885 | 0.316224326 | 0.751832245 | 0.970210096 |
| 3.238913072 | -0.316206717 | 0.75184561 | 0.970210096 |
| 3.227619256 | -0.316170477 | 0.751873115 | 0.970210096 |

| | | | |
| --- | --- | --- | --- |
| 0.403938512 | 0.316168566 | 0.751874565 | 0.970210096 |
| 0.571703561 | 0.316137867 | 0.751897866 | 0.970210096 |
| 1.021811018 | 0.316135929 | 0.751899337 | 0.970210096 |
| 0.435758427 | -0.316108958 | 0.751919807 | 0.970210096 |
| 2.099015675 | -0.316106089 | 0.751921985 | 0.970210096 |
| 3.239866151 | -0.316093757 | 0.751931345 | 0.970210096 |
| 1.41953129 | -0.316087939 | 0.751935761 | 0.970210096 |
| 2.081543615 | 0.316086829 | 0.751936604 | 0.970210096 |
| 0.194572628 | 0.316078501 | 0.751942925 | 0.970210096 |
| 0.274658026 | 0.316077663 | 0.751943561 | 0.970210096 |
| 1.070388899 | 0.316065359 | 0.751952899 | 0.970210096 |
| 1.617936107 | -0.31604758 | 0.751966394 | 0.970210096 |
| 1.142654515 | 0.316046416 | 0.751967277 | 0.970210096 |
| 0.123188454 | 0.316018128 | 0.751988748 | 0.970210096 |
| 3.236390625 | -0.316007739 | 0.751996634 | 0.970210096 |
| 3.236390625 | -0.316007739 | 0.751996634 | 0.970210096 |
| 0.677986307 | -0.316005343 | 0.751998453 | 0.970210096 |
| 0.080205635 | 0.315985754 | 0.752013321 | 0.970210096 |
| 0.708903464 | -0.315915401 | 0.752066722 | 0.970210096 |
| 0.535338573 | 0.315902659 | 0.752076394 | 0.970210096 |
| 1.610779695 | 0.315818201 | 0.752140502 | 0.970210096 |
| 1.973460311 | 0.315765011 | 0.752180878 | 0.970210096 |
| 0.305532821 | -0.315671469 | 0.752251885 | 0.970210096 |
| 0.458998035 | 0.315586518 | 0.752316372 | 0.970210096 |
| 0.384782597 | -0.315556709 | 0.752339001 | 0.970210096 |
| 0.062606511 | -0.315555135 | 0.752340196 | 0.970210096 |
| 0.357048253 | 0.315498872 | 0.752382908 | 0.970210096 |
| 0.422821162 | -0.315456817 | 0.752414834 | 0.970210096 |
| 0.522735056 | -0.315390359 | 0.752465286 | 0.970210096 |
| 0.208430986 | -0.315320721 | 0.752518154 | 0.970210096 |
| 0.658553953 | 0.315311437 | 0.752525202 | 0.970210096 |
| 2.66705912 | 0.315304789 | 0.752530249 | 0.970210096 |
| 0.134321723 | -0.315239214 | 0.752580034 | 0.970210096 |
| 0.134321723 | -0.315239214 | 0.752580034 | 0.970210096 |
| 0.134321723 | -0.315239214 | 0.752580034 | 0.970210096 |
| 0.134321723 | -0.315239214 | 0.752580034 | 0.970210096 |
| 0.096197427 | 0.315160033 | 0.75264015 | 0.970210096 |
| 0.191992008 | 0.315156528 | 0.752642811 | 0.970210096 |
| 2.078616543 | 0.315140376 | 0.752655073 | 0.970210096 |
| 0.277886446 | 0.31512859 | 0.752664022 | 0.970210096 |
| 2.102633533 | 0.315046733 | 0.752726172 | 0.970210096 |
| 0.146294882 | 0.315008988 | 0.75275483 | 0.970210096 |
| 1.614119251 | 0.314908187 | 0.752831365 | 0.970210096 |
| 0.139805499 | -0.314896549 | 0.752840202 | 0.970210096 |
| 3.232816032 | -0.314876169 | 0.752855676 | 0.970210096 |

| | | | |
|---|---|---|---|
| 1.668690168 | -0.314875606 | 0.752856104 | 0.970210096 |
| 0.295948243 | 0.314865482 | 0.752863791 | 0.970210096 |
| 0.539845545 | 0.314861434 | 0.752866865 | 0.970210096 |
| 0.196598989 | -0.314771693 | 0.752935006 | 0.970210096 |
| 1.645421619 | 0.314752743 | 0.752949395 | 0.970210096 |
| 1.054518693 | -0.314727784 | 0.752968347 | 0.970210096 |
| 2.725212819 | -0.314707422 | 0.752983808 | 0.970210096 |
| 2.725212819 | -0.314707422 | 0.752983808 | 0.970210096 |
| 0.178846092 | 0.314681516 | 0.75300348 | 0.970210096 |
| 0.280216827 | -0.314671018 | 0.753011451 | 0.970210096 |
| 3.234291721 | -0.314654815 | 0.753023755 | 0.970210096 |
| 0.203092069 | 0.314644143 | 0.753031859 | 0.970210096 |
| 0.184390444 | 0.314638981 | 0.753035778 | 0.970210096 |
| 0.279630562 | -0.314609762 | 0.753057967 | 0.970210096 |
| 1.527811997 | 0.314590238 | 0.753072792 | 0.970210096 |
| 0.438508791 | 0.314576115 | 0.753083517 | 0.970210096 |
| 0.219496617 | 0.314566421 | 0.753090878 | 0.970210096 |
| 0.531730338 | 0.314544191 | 0.753107759 | 0.970210096 |
| 2.066115573 | 0.314537175 | 0.753113086 | 0.970210096 |
| 2.678694991 | -0.31449463 | 0.753145395 | 0.970210096 |
| 0.206330893 | 0.314484909 | 0.753152777 | 0.970210096 |
| 3.23327804 | -0.31447522 | 0.753160134 | 0.970210096 |
| 1.020054085 | -0.314468163 | 0.753165493 | 0.970210096 |
| 0.454683383 | -0.314410316 | 0.753209422 | 0.970210096 |
| 0.336432697 | 0.314400661 | 0.753216754 | 0.970210096 |
| 0.923996205 | -0.314387871 | 0.753226467 | 0.970210096 |
| 0.388582452 | 0.314305014 | 0.75328939 | 0.970218716 |
| 3.240121877 | 0.31429253 | 0.753298871 | 0.970218716 |
| 0.839567371 | 0.314284792 | 0.753304748 | 0.970218716 |
| 2.75179969 | -0.314237524 | 0.753340645 | 0.970234216 |
| 0.290679744 | 0.314107774 | 0.753439185 | 0.970299265 |
| 2.652950016 | 0.314031086 | 0.753497429 | 0.970299265 |
| 3.231832427 | -0.313965219 | 0.753547455 | 0.970299265 |
| 1.593043858 | -0.313913881 | 0.753586448 | 0.970299265 |
| 0.365057522 | 0.313860927 | 0.753626667 | 0.970299265 |
| 0.249237732 | -0.313858208 | 0.753628733 | 0.970299265 |
| 0.314641936 | -0.313777078 | 0.753690355 | 0.970299265 |
| 2.111738414 | -0.313763478 | 0.753700685 | 0.970299265 |
| 0.074372787 | 0.313720645 | 0.75373322 | 0.970299265 |
| 1.597892173 | -0.31371646 | 0.753736398 | 0.970299265 |
| 2.649373602 | 0.313684556 | 0.753760631 | 0.970299265 |
| 0.461889401 | 0.313677334 | 0.753766117 | 0.970299265 |
| 0.145465364 | -0.313634137 | 0.75379893 | 0.970299265 |
| 0.454441346 | -0.313559853 | 0.753855355 | 0.970299265 |
| 1.626511132 | 0.313510717 | 0.75389268 | 0.970299265 |

| | | | |
|---:|---:|---:|---:|
| 0.1546818 | 0.313496462 | 0.753903508 | 0.970299265 |
| 0.370151904 | -0.313435627 | 0.753949721 | 0.970299265 |
| 0.406761763 | -0.313423806 | 0.7539587 | 0.970299265 |
| 0.480715317 | -0.31337788 | 0.753993588 | 0.970299265 |
| 0.327553481 | 0.313348735 | 0.754015728 | 0.970299265 |
| 0.773353103 | 0.313327982 | 0.754031493 | 0.970299265 |
| 3.228369003 | -0.313285111 | 0.754064061 | 0.970299265 |
| 0.153520513 | 0.313278109 | 0.75406938 | 0.970299265 |
| 1.137347308 | -0.313217795 | 0.7541152 | 0.970299265 |
| 0.666331749 | -0.313216686 | 0.754116043 | 0.970299265 |
| 0.375109252 | -0.313210774 | 0.754120533 | 0.970299265 |
| 1.59752433 | 0.313207647 | 0.754122909 | 0.970299265 |
| 0.322169512 | -0.31319077 | 0.75413573 | 0.970299265 |
| 1.130044563 | -0.313107612 | 0.754198906 | 0.970299265 |
| 0.389802006 | 0.313100124 | 0.754204595 | 0.970299265 |
| 0.206773109 | 0.313053896 | 0.754239716 | 0.970299265 |
| 3.238117781 | -0.313049502 | 0.754243053 | 0.970299265 |
| 0.208026363 | 0.313044015 | 0.754247222 | 0.970299265 |
| 0.127893087 | -0.313039905 | 0.754250345 | 0.970299265 |
| 2.171786657 | -0.313031547 | 0.754256695 | 0.970299265 |
| 0.245150079 | -0.312981047 | 0.754295061 | 0.970299265 |
| 0.120502627 | -0.312978751 | 0.754296806 | 0.970299265 |
| 0.212827397 | 0.312959406 | 0.754311504 | 0.970299265 |
| 0.987053611 | -0.312945743 | 0.754321884 | 0.970299265 |
| 0.583236146 | -0.312902286 | 0.7543549 | 0.970299472 |
| 0.228202944 | 0.312833149 | 0.754407429 | 0.970299472 |
| 1.55271214 | -0.312830729 | 0.754409268 | 0.970299472 |
| 1.112186182 | -0.312792179 | 0.754438558 | 0.970299472 |
| 0.354382633 | 0.312788478 | 0.75444137 | 0.970299472 |
| 2.089316988 | 0.312746259 | 0.754473448 | 0.970310035 |
| 0.792860854 | -0.312690778 | 0.754515602 | 0.970326648 |
| 1.730516904 | 0.312600424 | 0.754584256 | 0.970326648 |
| 1.316527114 | -0.312563218 | 0.754612527 | 0.970326648 |
| 0.569556172 | -0.312538385 | 0.754631396 | 0.970326648 |
| 1.600266235 | 0.312531063 | 0.75463696 | 0.970326648 |
| 0.700456086 | 0.312516815 | 0.754647786 | 0.970326648 |
| 0.563239669 | -0.312494995 | 0.754664366 | 0.970326648 |
| 1.602369482 | 0.312456293 | 0.754693774 | 0.970326648 |
| 0.47668223 | 0.312407903 | 0.754730545 | 0.970326648 |
| 0.628460997 | 0.312371092 | 0.754758517 | 0.970326648 |
| 2.030030699 | -0.312326979 | 0.754792039 | 0.970326648 |
| 0.196552405 | -0.312304572 | 0.754809065 | 0.970326648 |
| 1.525176492 | 0.312281845 | 0.754826336 | 0.970326648 |
| 0.190513584 | 0.312236389 | 0.754860879 | 0.970326648 |
| 0.227820059 | -0.31223263 | 0.754863735 | 0.970326648 |

| | | | |
|---|---|---|---|
| 0.324462684 | -0.312226736 | 0.754868215 | 0.970326648 |
| 0.230439599 | -0.312135712 | 0.754937387 | 0.970363717 |
| 0.391213387 | -0.312072778 | 0.754985214 | 0.970363717 |
| 2.670367463 | -0.312036016 | 0.755013152 | 0.970363717 |
| 2.042636986 | 0.312034856 | 0.755014034 | 0.970363717 |
| 0.400660355 | 0.312031762 | 0.755016385 | 0.970363717 |
| 1.219856193 | 0.311975923 | 0.755058821 | 0.970387582 |
| 3.239754499 | 0.311898037 | 0.755118015 | 0.970416435 |
| 2.074480832 | 0.31180617 | 0.755187835 | 0.970416435 |
| 1.153801172 | 0.311775991 | 0.755210772 | 0.970416435 |
| 0.506206775 | 0.311728105 | 0.755247167 | 0.970416435 |
| 3.231022309 | -0.311718328 | 0.755254598 | 0.970416435 |
| 0.331200905 | -0.311661789 | 0.755297571 | 0.970416435 |
| 1.716856863 | -0.311656494 | 0.755301595 | 0.970416435 |
| 0.148707436 | -0.311648422 | 0.75530773 | 0.970416435 |
| 1.528311292 | -0.311630039 | 0.755321702 | 0.970416435 |
| 0.635377642 | -0.31158894 | 0.75535294 | 0.970416435 |
| 0.577944103 | 0.311553397 | 0.755379956 | 0.970416435 |
| 1.195310097 | -0.311539982 | 0.755390152 | 0.970416435 |
| 0.330360889 | -0.311501622 | 0.75541931 | 0.970416435 |
| 2.687277549 | -0.311481756 | 0.75543441 | 0.970416435 |
| 0.449200917 | 0.311475338 | 0.755439288 | 0.970416435 |
| 0.163343549 | -0.311406905 | 0.755491306 | 0.970422063 |
| 2.105998386 | 0.311406773 | 0.755491406 | 0.970422063 |
| 2.042203966 | -0.311300825 | 0.75557194 | 0.970458842 |
| 0.187068167 | 0.311291775 | 0.755578819 | 0.970458842 |
| 1.648984702 | 0.311221511 | 0.755632231 | 0.970458842 |
| 0.311267631 | -0.311195423 | 0.755652062 | 0.970458842 |
| 0.331819273 | -0.311181159 | 0.755662905 | 0.970458842 |
| 2.705768887 | 0.311162648 | 0.755676977 | 0.970458842 |
| 3.235520708 | 0.311130441 | 0.75570146 | 0.970458842 |
| 1.56194386 | 0.311117906 | 0.755710989 | 0.970458842 |
| 0.790152715 | 0.311068509 | 0.755748541 | 0.970476412 |
| 0.317689431 | 0.310973785 | 0.755820551 | 0.970519907 |
| 0.442346537 | -0.310961155 | 0.755830153 | 0.970519907 |
| 2.148550064 | -0.310880919 | 0.75589115 | 0.970567579 |
| 0.455840443 | 0.310737237 | 0.756000387 | 0.970577097 |
| 2.126595196 | -0.310656098 | 0.756062076 | 0.970577097 |
| 0.253065796 | -0.310649065 | 0.756067423 | 0.970577097 |
| 2.069107251 | -0.310623321 | 0.756086996 | 0.970577097 |
| 0.401937611 | -0.310619979 | 0.756089537 | 0.970577097 |
| 0.401937611 | -0.310619979 | 0.756089537 | 0.970577097 |
| 0.401937611 | -0.310619979 | 0.756089537 | 0.970577097 |
| 0.401937611 | -0.310619979 | 0.756089537 | 0.970577097 |
| 2.142967751 | -0.310558885 | 0.756135987 | 0.97060608 |

| | | | |
| ---: | ---: | ---: | ---: |
| 1.70936221 | 0.310376809 | 0.756274428 | 0.970613567 |
| 1.185821433 | -0.310364209 | 0.756284008 | 0.970613567 |
| 0.151463251 | 0.310310286 | 0.75632501 | 0.970613567 |
| 0.354479983 | -0.310306218 | 0.756328103 | 0.970613567 |
| 0.964891278 | 0.310272948 | 0.756353401 | 0.970613567 |
| 1.106324941 | 0.310270908 | 0.756354952 | 0.970613567 |
| 1.591081244 | 0.310257892 | 0.75636485 | 0.970613567 |
| 1.676087054 | -0.310242425 | 0.756376611 | 0.970613567 |
| 1.201949348 | 0.310132554 | 0.756460157 | 0.970613567 |
| 2.066024218 | 0.310132058 | 0.756460535 | 0.970613567 |
| 1.623435223 | -0.310109511 | 0.75647768 | 0.970613567 |
| 0.178888337 | 0.310096199 | 0.756487803 | 0.970613567 |
| 0.739553808 | -0.310038582 | 0.756531617 | 0.970613567 |
| 1.140245521 | 0.310011664 | 0.756552087 | 0.970613567 |
| 0.213644759 | 0.309977358 | 0.756578175 | 0.970613567 |
| 0.165635615 | 0.309966194 | 0.756586664 | 0.970613567 |
| 0.160550749 | -0.30989418 | 0.756641428 | 0.970613567 |
| 2.805695981 | 0.309859732 | 0.756667626 | 0.970613567 |
| 0.422337717 | -0.30979971 | 0.756713272 | 0.970613567 |
| 1.165628516 | 0.309797406 | 0.756715024 | 0.970613567 |
| 3.235145748 | -0.309782455 | 0.756726394 | 0.970613567 |
| 0.222518846 | -0.30976962 | 0.756736156 | 0.970613567 |
| 0.314336996 | 0.309748534 | 0.756752192 | 0.970613567 |
| 0.162776246 | -0.309673232 | 0.756809461 | 0.970613567 |
| 1.612033598 | 0.309668707 | 0.756812902 | 0.970613567 |
| 1.620137654 | -0.309650904 | 0.756826442 | 0.970613567 |
| 0.222361469 | -0.309648147 | 0.756828538 | 0.970613567 |
| 1.600134845 | 0.309600309 | 0.756864921 | 0.970613567 |
| 0.165242479 | 0.309599196 | 0.756865768 | 0.970613567 |
| 0.219837857 | 0.309594012 | 0.75686971 | 0.970613567 |
| 0.430047165 | 0.309535013 | 0.756914582 | 0.970613567 |
| 0.834919804 | 0.309499158 | 0.756941853 | 0.970613567 |
| 0.741577935 | -0.309493421 | 0.756946216 | 0.970613567 |
| 3.232671128 | -0.309467627 | 0.756965834 | 0.970613567 |
| 0.32152899 | 0.30936475 | 0.757044081 | 0.970613567 |
| 1.593702435 | -0.309360316 | 0.757047454 | 0.970613567 |
| 3.232920668 | 0.309344608 | 0.757059402 | 0.970613567 |
| 0.722532157 | 0.309294908 | 0.757097204 | 0.970613567 |
| 0.455744817 | 0.309277122 | 0.757110733 | 0.970613567 |
| 2.044231176 | 0.309268295 | 0.757117447 | 0.970613567 |
| 0.250092718 | 0.309264151 | 0.757120598 | 0.970613567 |
| 2.72503447 | -0.309154392 | 0.757204085 | 0.970689989 |
| 1.190806219 | -0.309098971 | 0.757246242 | 0.970708425 |
| 0.352304119 | -0.308993002 | 0.75732685 | 0.970708425 |
| 1.704793265 | -0.308942302 | 0.757365417 | 0.970708425 |

| | | | |
|---|---|---|---|
| 0.559353483 | -0.308933597 | 0.75737204 | 0.970708425 |
| 1.701216974 | 0.308925138 | 0.757378474 | 0.970708425 |
| 0.480427185 | 0.30890103 | 0.757396814 | 0.970708425 |
| 0.26184335 | -0.308861755 | 0.757426691 | 0.970708425 |
| 2.651165219 | 0.308855941 | 0.757431113 | 0.970708425 |
| 0.530871465 | -0.308853012 | 0.757433341 | 0.970708425 |
| 0.187898525 | -0.308771071 | 0.757495677 | 0.970714514 |
| 0.197227091 | 0.30874342 | 0.757516712 | 0.970714514 |
| 0.792991641 | 0.308734996 | 0.757523121 | 0.970714514 |
| 0.362814952 | -0.30872123 | 0.757533593 | 0.970714514 |
| 1.776639446 | -0.308595317 | 0.757629384 | 0.970806665 |
| 2.731441702 | 0.308554125 | 0.757660722 | 0.970816225 |
| 0.388106049 | 0.308494561 | 0.757706038 | 0.970843283 |
| 0.147453563 | 0.308434491 | 0.757751741 | 0.970843283 |
| 0.470857117 | -0.308432213 | 0.757753474 | 0.970843283 |
| 0.295812384 | 0.308375585 | 0.757796557 | 0.970847755 |
| 2.693709742 | 0.308364194 | 0.757805224 | 0.970847755 |
| 0.441533294 | -0.308313946 | 0.757843455 | 0.970847755 |
| 0.389330409 | -0.308296868 | 0.757856449 | 0.970847755 |
| 0.471641831 | 0.308270703 | 0.757876357 | 0.970847755 |
| 0.135995451 | 0.308211989 | 0.75792103 | 0.970849373 |
| 2.697071536 | 0.308201039 | 0.757929362 | 0.970849373 |
| 3.230350812 | 0.308173656 | 0.757950197 | 0.970849373 |
| 2.697703364 | 0.308093347 | 0.758011304 | 0.970849373 |
| 0.216271344 | 0.30803722 | 0.758054011 | 0.970849373 |
| 0.224937891 | 0.307965649 | 0.758108471 | 0.970849373 |
| 0.445316774 | 0.307952282 | 0.758118642 | 0.970849373 |
| 3.235001957 | 0.30792053 | 0.758142803 | 0.970849373 |
| 0.21519636 | 0.307882029 | 0.758172101 | 0.970849373 |
| 0.674534247 | 0.30788054 | 0.758173234 | 0.970849373 |
| 1.65692047 | 0.307871173 | 0.758180361 | 0.970849373 |
| 0.189268143 | -0.307823886 | 0.758216345 | 0.970849373 |
| 1.119882364 | 0.307678466 | 0.758327007 | 0.970849373 |
| 3.237529506 | 0.307658227 | 0.758342409 | 0.970849373 |
| 3.24061701 | 0.307647968 | 0.758350216 | 0.970849373 |
| 3.231368478 | -0.307567452 | 0.75841149 | 0.970849373 |
| 3.231368478 | -0.307567452 | 0.75841149 | 0.970849373 |
| 0.303662231 | -0.307513542 | 0.758452517 | 0.970849373 |
| 3.229809135 | 0.307510343 | 0.758454951 | 0.970849373 |
| 0.157265781 | 0.307508341 | 0.758456475 | 0.970849373 |
| 0.36628729 | -0.307436098 | 0.758511456 | 0.970849373 |
| 0.30029907 | 0.307415329 | 0.758527262 | 0.970849373 |
| 2.109258057 | 0.307386881 | 0.758548913 | 0.970849373 |
| 0.17935856 | 0.307365657 | 0.758565065 | 0.970849373 |
| 0.342906768 | -0.307361844 | 0.758567968 | 0.970849373 |

| | | | |
|---|---|---|---|
| 1.048640338 | 0.307347115 | 0.758579178 | 0.970849373 |
| 0.933760582 | -0.307342625 | 0.758582595 | 0.970849373 |
| 1.111970788 | -0.307341032 | 0.758583807 | 0.970849373 |
| 0.258802994 | -0.307332408 | 0.75859037 | 0.970849373 |
| 0.224814807 | 0.307292061 | 0.758621078 | 0.970849373 |
| 3.239404693 | 0.30725384 | 0.758650167 | 0.970849373 |
| 0.546218245 | -0.30723617 | 0.758663617 | 0.970849373 |
| 0.102413672 | -0.307233554 | 0.758665607 | 0.970849373 |
| 2.738862054 | -0.307143439 | 0.758734195 | 0.970906585 |
| 0.212132182 | 0.30706775 | 0.758791804 | 0.970924954 |
| 3.228051059 | 0.307048627 | 0.75880636 | 0.970924954 |
| 1.197359382 | 0.306990862 | 0.758850328 | 0.970924954 |
| 2.744160838 | -0.306978023 | 0.7588601 | 0.970924954 |
| 0.357113714 | 0.306940752 | 0.75888847 | 0.970924954 |
| 0.641401873 | -0.306936334 | 0.758891832 | 0.970924954 |
| 2.650876843 | 0.306818352 | 0.758981639 | 0.970968096 |
| 0.432813901 | 0.306772446 | 0.759016583 | 0.970968096 |
| 2.712527506 | 0.306764918 | 0.759022313 | 0.970968096 |
| 3.237417412 | -0.306745537 | 0.759037066 | 0.970968096 |
| 0.809052489 | -0.306735167 | 0.75904496 | 0.970968096 |
| 0.157884378 | -0.306685386 | 0.759082854 | 0.970986021 |
| 2.082709056 | 0.306603365 | 0.759145292 | 0.970996099 |
| 0.385426848 | -0.306592942 | 0.759153226 | 0.970996099 |
| 0.666328253 | -0.306580919 | 0.759162379 | 0.970996099 |
| 3.231285934 | -0.306546761 | 0.759188382 | 0.970998813 |
| 2.675262079 | 0.306462675 | 0.759252394 | 0.971041182 |
| 1.200680337 | 0.3064405 | 0.759269276 | 0.971041182 |
| 0.389446456 | -0.306318653 | 0.759362038 | 0.971127105 |
| 0.386080091 | -0.306289503 | 0.759384231 | 0.971127105 |
| 0.524057623 | 0.30615172 | 0.75948913 | 0.971176246 |
| 0.086541914 | -0.306112117 | 0.759519283 | 0.971176246 |
| 0.604358928 | 0.306040308 | 0.759573956 | 0.971176246 |
| 1.623635765 | -0.305921898 | 0.759664113 | 0.971176246 |
| 3.22723441 | 0.305912957 | 0.759670921 | 0.971176246 |
| 0.246468505 | -0.305911144 | 0.759672301 | 0.971176246 |
| 0.558675735 | -0.30588008 | 0.759695953 | 0.971176246 |
| 0.50023845 | 0.30576752 | 0.75978166 | 0.971176246 |
| 0.50023845 | 0.30576752 | 0.75978166 | 0.971176246 |
| 0.50023845 | 0.30576752 | 0.75978166 | 0.971176246 |
| 0.61607055 | -0.305753299 | 0.759792489 | 0.971176246 |
| 0.866690247 | 0.305699704 | 0.759833299 | 0.971176246 |
| 0.271573717 | 0.305600599 | 0.759908765 | 0.971176246 |
| 0.994518451 | 0.305498422 | 0.759986572 | 0.971176246 |
| 2.732479484 | 0.30548309 | 0.759998247 | 0.971176246 |
| 2.092008394 | -0.30546363 | 0.760013066 | 0.971176246 |

| | | | |
|---|---|---|---|
| 2.692736421 | 0.305431224 | 0.760037744 | 0.971176246 |
| 3.22787627 | -0.305405165 | 0.760057589 | 0.971176246 |
| 0.189978275 | -0.305380785 | 0.760076154 | 0.971176246 |
| 3.241898868 | 0.305319775 | 0.760122617 | 0.971176246 |
| 0.378005626 | 0.305268777 | 0.760161454 | 0.971176246 |
| 0.398646863 | -0.305237753 | 0.760185081 | 0.971176246 |
| 2.657762405 | -0.305219463 | 0.76019901 | 0.971176246 |
| 0.091183006 | -0.305219043 | 0.760199329 | 0.971176246 |
| 1.571728563 | 0.3052116 | 0.760204998 | 0.971176246 |
| 0.629822565 | 0.30520778 | 0.760207907 | 0.971176246 |
| 1.197954371 | 0.305059291 | 0.760320995 | 0.971176246 |
| 2.660907967 | -0.305044669 | 0.760332132 | 0.971176246 |
| 0.462895407 | -0.305037276 | 0.760337762 | 0.971176246 |
| 0.840521867 | -0.305034886 | 0.760339582 | 0.971176246 |
| 3.239427291 | 0.304897457 | 0.760444253 | 0.971176246 |
| 0.325871406 | 0.304895284 | 0.760445908 | 0.971176246 |
| 0.404334654 | 0.304858661 | 0.760473802 | 0.971176246 |
| 0.382445557 | -0.304857671 | 0.760474556 | 0.971176246 |
| 0.623009466 | -0.304855277 | 0.760476379 | 0.971176246 |
| 0.242833007 | -0.30484995 | 0.760480436 | 0.971176246 |
| 2.668408494 | -0.30482316 | 0.760500842 | 0.971176246 |
| 0.114414211 | -0.304798518 | 0.76051961 | 0.971176246 |
| 1.082270819 | 0.304792446 | 0.760524235 | 0.971176246 |
| 0.881387694 | 0.304771641 | 0.760540082 | 0.971176246 |
| 0.904562291 | 0.304765062 | 0.760545093 | 0.971176246 |
| 0.118554625 | 0.30470132 | 0.760593644 | 0.971176246 |
| 0.198959916 | -0.304683146 | 0.760607487 | 0.971176246 |
| 0.36239787 | 0.304666116 | 0.760620459 | 0.971176246 |
| 0.736672196 | -0.304643325 | 0.760637819 | 0.971176246 |
| 0.431854009 | 0.3046097 | 0.760663431 | 0.971176246 |
| 2.069605238 | -0.304594488 | 0.760675019 | 0.971176246 |
| 0.442631076 | -0.30455294 | 0.760706667 | 0.971176246 |
| 1.276806643 | 0.304546223 | 0.760711783 | 0.971176246 |
| 0.334064365 | -0.304501072 | 0.760746176 | 0.971176246 |
| 0.843243468 | 0.304474609 | 0.760766334 | 0.971176246 |
| 2.652587161 | 0.304431359 | 0.76079928 | 0.971176246 |
| 0.431607805 | 0.304424573 | 0.760804449 | 0.971176246 |
| 2.10789445 | 0.304402974 | 0.760820902 | 0.971176246 |
| 2.674801163 | -0.304382644 | 0.760836389 | 0.971176246 |
| 1.014430297 | 0.304381238 | 0.76083746 | 0.971176246 |
| 1.611522523 | 0.304351203 | 0.760860339 | 0.971176246 |
| 0.764437435 | 0.304318401 | 0.760885328 | 0.971176246 |
| 3.24167665 | 0.304299037 | 0.760900079 | 0.971176246 |
| 2.102801595 | -0.304088281 | 0.761060634 | 0.971176246 |
| 0.132175063 | -0.304075889 | 0.761070075 | 0.971176246 |

| | | | |
|---|---|---|---|
| 0.108103224 | 0.30397818 | 0.761144515 | 0.971176246 |
| 1.2461481 | 0.303966758 | 0.761153217 | 0.971176246 |
| 1.665930909 | 0.303935395 | 0.761177111 | 0.971176246 |
| 0.635271081 | 0.303934572 | 0.761177739 | 0.971176246 |
| 1.151777995 | -0.303931495 | 0.761180083 | 0.971176246 |
| 0.282296777 | -0.303923874 | 0.761185889 | 0.971176246 |
| 2.708607446 | -0.30389048 | 0.761211331 | 0.971176246 |
| 2.148037597 | -0.303878594 | 0.761220387 | 0.971176246 |
| 0.475819037 | -0.303872858 | 0.761224757 | 0.971176246 |
| 2.117069421 | -0.303845291 | 0.76124576 | 0.971176246 |
| 2.083125651 | -0.303764099 | 0.76130762 | 0.971176246 |
| 0.561627416 | -0.303760487 | 0.761310372 | 0.971176246 |
| 0.173422852 | -0.30375523 | 0.761314377 | 0.971176246 |
| 0.349747334 | 0.303754907 | 0.761314623 | 0.971176246 |
| 1.075404122 | -0.303683122 | 0.761369318 | 0.971176246 |
| 1.588700846 | 0.303653262 | 0.761392069 | 0.971176246 |
| 0.400822371 | 0.303652776 | 0.76139244 | 0.971176246 |
| 0.355603632 | 0.303596666 | 0.761435192 | 0.971176246 |
| 0.450475278 | -0.303540337 | 0.761478112 | 0.971176246 |
| 3.239417029 | -0.303500641 | 0.761508359 | 0.971176246 |
| 2.120391395 | -0.303476363 | 0.761526858 | 0.971176246 |
| 2.683831637 | -0.303464972 | 0.761535538 | 0.971176246 |
| 0.561518545 | -0.303383565 | 0.761597569 | 0.971176246 |
| 0.250991884 | 0.303357086 | 0.761617746 | 0.971176246 |
| 0.351827246 | 0.303334754 | 0.761634764 | 0.971176246 |
| 1.190347643 | -0.303263352 | 0.761689173 | 0.971176246 |
| 0.353404303 | -0.303257414 | 0.761693697 | 0.971176246 |
| 0.777477211 | -0.30321949 | 0.761722597 | 0.971176246 |
| 3.234536592 | 0.303195257 | 0.761741063 | 0.971176246 |
| 3.234536592 | 0.303195257 | 0.761741063 | 0.971176246 |
| 0.528362429 | 0.303191567 | 0.761743875 | 0.971176246 |
| 1.602724441 | 0.303113807 | 0.761803133 | 0.971176246 |
| 2.122083247 | -0.303072614 | 0.761834524 | 0.971176246 |
| 2.090382681 | 0.303035264 | 0.761862987 | 0.971176246 |
| 3.227811144 | -0.302881017 | 0.761980538 | 0.971176246 |
| 3.234446509 | 0.302853021 | 0.762001875 | 0.971176246 |
| 1.374102993 | -0.302838672 | 0.762012811 | 0.971176246 |
| 3.233297671 | 0.302816404 | 0.762029782 | 0.971176246 |
| 0.171469981 | 0.302801959 | 0.76204079 | 0.971176246 |
| 0.176008728 | 0.30279348 | 0.762047253 | 0.971176246 |
| 0.639187704 | 0.302768494 | 0.762066295 | 0.971176246 |
| 0.333588938 | -0.302752132 | 0.762078766 | 0.971176246 |
| 2.68858655 | 0.302728778 | 0.762096565 | 0.971176246 |
| 0.41993723 | 0.302724319 | 0.762099963 | 0.971176246 |
| 1.300661946 | 0.302723965 | 0.762100233 | 0.971176246 |

| | | | |
| --- | --- | --- | --- |
| 1.148882733 | 0.302706701 | 0.762113391 | 0.971176246 |
| 0.32897881 | -0.302700128 | 0.7621184 | 0.971176246 |
| 0.212069037 | 0.302691939 | 0.762124641 | 0.971176246 |
| 0.418316148 | -0.302691767 | 0.762124773 | 0.971176246 |
| 0.541945863 | -0.30268712 | 0.762128314 | 0.971176246 |
| 0.139453479 | 0.302667272 | 0.762143442 | 0.971176246 |
| 3.227695255 | -0.302663358 | 0.762146425 | 0.971176246 |
| 3.230619355 | 0.302638148 | 0.762165639 | 0.971176246 |
| 0.295957331 | -0.302610451 | 0.762186749 | 0.971176246 |
| 3.230235617 | 0.302580851 | 0.762209309 | 0.971176246 |
| 0.401489501 | 0.302545822 | 0.762236008 | 0.971176246 |
| 0.162264276 | -0.302497848 | 0.762272574 | 0.971176246 |
| 2.215898507 | 0.302489281 | 0.762279103 | 0.971176246 |
| 3.229549789 | -0.302476252 | 0.762289034 | 0.971176246 |
| 0.417469286 | -0.302225678 | 0.762480031 | 0.971328941 |
| 0.495831653 | -0.302200711 | 0.762499062 | 0.971328941 |
| 0.533882965 | -0.302179295 | 0.762515387 | 0.971328941 |
| 0.188883783 | 0.302176531 | 0.762517494 | 0.971328941 |
| 1.18293541 | 0.302038977 | 0.762622351 | 0.971328941 |
| 0.180987761 | -0.302002077 | 0.76265048 | 0.971328941 |
| 1.598278707 | 0.301952862 | 0.762687997 | 0.971328941 |
| 1.566496939 | -0.301842589 | 0.762772063 | 0.971328941 |
| 0.27810948 | 0.301840037 | 0.762774008 | 0.971328941 |
| 2.111753273 | -0.301820533 | 0.762788877 | 0.971328941 |
| 0.45215071 | 0.301813642 | 0.762794131 | 0.971328941 |
| 1.514882429 | 0.301751996 | 0.762841128 | 0.971328941 |
| 3.232786737 | -0.301695827 | 0.76288395 | 0.971328941 |
| 0.123930515 | -0.301681664 | 0.762894747 | 0.971328941 |
| 1.22431174 | -0.301546376 | 0.762997891 | 0.971328941 |
| 1.160224125 | 0.301521559 | 0.763016813 | 0.971328941 |
| 0.679943931 | -0.301483658 | 0.76304571 | 0.971328941 |
| 0.221727309 | -0.301453621 | 0.763068611 | 0.971328941 |
| 1.115125052 | 0.301448549 | 0.763072478 | 0.971328941 |
| 1.277909941 | -0.301420031 | 0.763094222 | 0.971328941 |
| 3.237215313 | -0.301401445 | 0.763108392 | 0.971328941 |
| 0.760069391 | 0.30135213 | 0.763145993 | 0.971328941 |
| 0.352057824 | 0.301347293 | 0.763149682 | 0.971328941 |
| 0.253692542 | -0.301338411 | 0.763156453 | 0.971328941 |
| 2.698899516 | -0.301261489 | 0.763215105 | 0.971328941 |
| 0.301237115 | 0.301257822 | 0.763217901 | 0.971328941 |
| 0.154381352 | -0.301223813 | 0.763243832 | 0.971328941 |
| 0.319417073 | 0.301193064 | 0.763267279 | 0.971328941 |
| 0.123062946 | -0.301191524 | 0.763268453 | 0.971328941 |
| 2.11143538 | 0.301164811 | 0.763288822 | 0.971328941 |
| 2.134581924 | -0.301154639 | 0.763296578 | 0.971328941 |

| | | | |
|---|---|---|---|
| 0.586533677 | -0.301138753 | 0.763308691 | 0.971328941 |
| 0.970967549 | 0.30113865 | 0.76330877 | 0.971328941 |
| 1.202636833 | 0.301129358 | 0.763315855 | 0.971328941 |
| 0.304648418 | -0.301082072 | 0.763351912 | 0.971328941 |
| 0.31464083 | 0.30107921 | 0.763354094 | 0.971328941 |
| 2.087161672 | -0.301066331 | 0.763363915 | 0.971328941 |
| 0.222134941 | 0.300995518 | 0.763417912 | 0.971328941 |
| 1.547713556 | -0.300965846 | 0.763440539 | 0.971328941 |
| 0.602596778 | 0.300934309 | 0.763464588 | 0.971328941 |
| 3.239904707 | 0.300861235 | 0.763520312 | 0.971328941 |
| 3.239904707 | 0.300861235 | 0.763520312 | 0.971328941 |
| 2.83355608 | 0.300788519 | 0.763575764 | 0.971328941 |
| 0.717516051 | 0.300774437 | 0.763586503 | 0.971328941 |
| 2.673269115 | -0.300756814 | 0.763599942 | 0.971328941 |
| 1.148165266 | 0.300711894 | 0.763634198 | 0.971328941 |
| 2.09882321 | 0.300692337 | 0.763649113 | 0.971328941 |
| 0.508421413 | 0.300640834 | 0.76368839 | 0.971328941 |
| 2.687936403 | -0.300599371 | 0.763720012 | 0.971328941 |
| 3.227042843 | -0.300574892 | 0.76373868 | 0.971328941 |
| 1.647748884 | 0.300565511 | 0.763745834 | 0.971328941 |
| 0.282099382 | -0.300541962 | 0.763763794 | 0.971328941 |
| 1.048153381 | -0.300431225 | 0.763848249 | 0.971328941 |
| 0.225129401 | 0.300391506 | 0.763878542 | 0.971328941 |
| 3.237905614 | 0.300258045 | 0.763980333 | 0.971328941 |
| 3.231198489 | -0.30024924 | 0.763987049 | 0.971328941 |
| 1.565125299 | -0.300115715 | 0.764088893 | 0.971328941 |
| 1.96146139 | 0.300078055 | 0.764117618 | 0.971328941 |
| 0.081098809 | -0.300068834 | 0.764124652 | 0.971328941 |
| 0.310800291 | -0.3000667 | 0.764126279 | 0.971328941 |
| 1.128990813 | -0.300005792 | 0.764172738 | 0.971328941 |
| 0.787607456 | -0.299998197 | 0.764178531 | 0.971328941 |
| 0.657335174 | 0.299970782 | 0.764199443 | 0.971328941 |
| 1.059910897 | -0.299964025 | 0.764204597 | 0.971328941 |
| 2.137799444 | -0.299850396 | 0.764291272 | 0.971328941 |
| 0.473092196 | -0.299844892 | 0.764295471 | 0.971328941 |
| 1.609118069 | -0.299795163 | 0.764333405 | 0.971328941 |
| 1.633652606 | -0.299780089 | 0.764344904 | 0.971328941 |
| 0.164695682 | 0.29975637 | 0.764362997 | 0.971328941 |
| 1.267656754 | -0.299726093 | 0.764386094 | 0.971328941 |
| 0.232218625 | 0.29970141 | 0.764404923 | 0.971328941 |
| 3.232344183 | 0.299687969 | 0.764415176 | 0.971328941 |
| 0.447814303 | -0.29968141 | 0.76442018 | 0.971328941 |
| 1.064179976 | -0.299677144 | 0.764423434 | 0.971328941 |
| 0.556634886 | 0.299655573 | 0.76443989 | 0.971328941 |
| 1.22903287 | 0.2996516 | 0.764442921 | 0.971328941 |

| | | | |
|---|---|---|---|
| 3.231118346 | -0.299645784 | 0.764447358 | 0.971328941 |
| 3.231118346 | -0.299645784 | 0.764447358 | 0.971328941 |
| 1.333291714 | -0.299645756 | 0.764447379 | 0.971328941 |
| 3.239855409 | -0.29964221 | 0.764450084 | 0.971328941 |
| 0.388297623 | -0.299616916 | 0.76446938 | 0.971328941 |
| 0.237883249 | -0.299613766 | 0.764471782 | 0.971328941 |
| 2.075809154 | 0.299609203 | 0.764475263 | 0.971328941 |
| 0.734631283 | 0.299558848 | 0.764513678 | 0.971328941 |
| 0.499006358 | 0.299556188 | 0.764515707 | 0.971328941 |
| 3.231937507 | 0.29948271 | 0.764571762 | 0.971328941 |
| 0.122450757 | -0.299453546 | 0.764594012 | 0.971328941 |
| 0.314226649 | 0.299421684 | 0.764618319 | 0.971328941 |
| 3.227983969 | -0.299420842 | 0.764618962 | 0.971328941 |
| 1.059075327 | -0.299402791 | 0.764632733 | 0.971328941 |
| 0.33796603 | -0.299372983 | 0.764655474 | 0.971328941 |
| 3.232143248 | 0.299369458 | 0.764658163 | 0.971328941 |
| 0.389529494 | -0.299365981 | 0.764660815 | 0.971328941 |
| 1.297587814 | -0.29935306 | 0.764670674 | 0.971328941 |
| 0.511785526 | 0.299333144 | 0.764685868 | 0.971328941 |
| 0.190698276 | 0.299253884 | 0.764746338 | 0.971328941 |
| 0.332678423 | 0.299172052 | 0.764808772 | 0.971328941 |
| 0.109046012 | -0.299161887 | 0.764816528 | 0.971328941 |
| 2.051149753 | 0.299157414 | 0.764819941 | 0.971328941 |
| 0.225122626 | -0.299124319 | 0.764845191 | 0.971328941 |
| 0.470355857 | 0.299122936 | 0.764846247 | 0.971328941 |
| 0.156885508 | 0.299105168 | 0.764859803 | 0.971328941 |
| 0.094685985 | -0.299092354 | 0.76486958 | 0.971328941 |
| 0.13735772 | 0.298943853 | 0.764982886 | 0.971421526 |
| 1.683923875 | 0.298934175 | 0.764990271 | 0.971421526 |
| 0.727894428 | 0.298786623 | 0.765102859 | 0.971534152 |
| 1.161497187 | -0.29874016 | 0.765138312 | 0.971534743 |
| 0.231658574 | -0.29871748 | 0.765155619 | 0.971534743 |
| 0.420507325 | -0.298690974 | 0.765175844 | 0.971534743 |
| 1.70777594 | -0.298660754 | 0.765198905 | 0.971534743 |
| 0.174251454 | 0.298387152 | 0.765407694 | 0.971769486 |
| 0.140932602 | 0.298281901 | 0.765488017 | 0.971798922 |
| 2.708760186 | 0.298268313 | 0.765498387 | 0.971798922 |
| 0.399419353 | -0.298235032 | 0.765523786 | 0.971798922 |
| 0.288063498 | 0.298231494 | 0.765526486 | 0.971798922 |
| 0.733881334 | 0.298193825 | 0.765555234 | 0.971805074 |
| 0.496567984 | -0.298136866 | 0.765598705 | 0.971808239 |
| 1.28706225 | 0.298021377 | 0.765686848 | 0.971808239 |
| 0.250845224 | -0.297930526 | 0.765756189 | 0.971808239 |
| 0.326158238 | -0.297916885 | 0.7657666 | 0.971808239 |
| 2.666757587 | -0.297844922 | 0.765821527 | 0.971808239 |

| | | | |
|---|---|---|---|
| 3.232417597 | -0.297767256 | 0.765880807 | 0.971808239 |
| 1.10734922 | -0.29767054 | 0.76595463 | 0.971808239 |
| 1.172860998 | -0.297647764 | 0.765972016 | 0.971808239 |
| 2.122109266 | 0.297640057 | 0.765977899 | 0.971808239 |
| 2.076119772 | 0.297631532 | 0.765984405 | 0.971808239 |
| 3.228853951 | 0.297629765 | 0.765985754 | 0.971808239 |
| 0.145861676 | -0.297594343 | 0.766012793 | 0.971808239 |
| 3.23611999 | -0.297585799 | 0.766019315 | 0.971808239 |
| 1.1233406 | -0.297583763 | 0.766020868 | 0.971808239 |
| 1.205216281 | -0.297500825 | 0.766084178 | 0.971808239 |
| 3.227766099 | -0.297482714 | 0.766098003 | 0.971808239 |
| 2.674450548 | -0.297397601 | 0.766162975 | 0.971808239 |
| 0.291502016 | -0.297387386 | 0.766170773 | 0.971808239 |
| 0.092684626 | -0.29737164 | 0.766182793 | 0.971808239 |
| 2.125932138 | -0.29735143 | 0.766198221 | 0.971808239 |
| 0.131865995 | -0.297285664 | 0.766248425 | 0.971808239 |
| 1.655038163 | -0.297281527 | 0.766251584 | 0.971808239 |
| 0.205832705 | 0.297275542 | 0.766256153 | 0.971808239 |
| 0.30545373 | -0.29721982 | 0.766298691 | 0.971808239 |
| 0.073955404 | -0.297180698 | 0.766328557 | 0.971808239 |
| 3.233016926 | -0.297159393 | 0.766344822 | 0.971808239 |
| 0.531039038 | 0.297150301 | 0.766351763 | 0.971808239 |
| 0.607938449 | -0.297094633 | 0.766394262 | 0.971808239 |
| 1.015871227 | -0.297084873 | 0.766401713 | 0.971808239 |
| 0.733189395 | 0.297027369 | 0.766445614 | 0.971808239 |
| 1.61393591 | 0.297009037 | 0.76645961 | 0.971808239 |
| 0.422747505 | -0.296975924 | 0.766484891 | 0.971808239 |
| 0.430307381 | 0.296921968 | 0.766526084 | 0.971808239 |
| 2.143707078 | 0.296889383 | 0.766550962 | 0.971808239 |
| 0.210085063 | -0.296835455 | 0.766592135 | 0.971808239 |
| 0.892694739 | -0.296825872 | 0.766599452 | 0.971808239 |
| 0.122706479 | -0.296806923 | 0.76661392 | 0.971808239 |
| 0.232014897 | 0.296766702 | 0.766644629 | 0.971808239 |
| 2.058833119 | -0.296757245 | 0.766651849 | 0.971808239 |
| 2.168857515 | 0.296730079 | 0.766672591 | 0.971808239 |
| 0.431058726 | 0.296700927 | 0.766694849 | 0.971808239 |
| 1.594023135 | -0.296677995 | 0.766712359 | 0.971808239 |
| 0.121024095 | -0.296676678 | 0.766713364 | 0.971808239 |
| 3.237974272 | 0.296658535 | 0.766727217 | 0.971808239 |
| 2.70108521 | 0.296607328 | 0.766766315 | 0.971808239 |
| 0.190993528 | 0.296576271 | 0.766790029 | 0.971808239 |
| 0.151270691 | -0.296545068 | 0.766813854 | 0.971808239 |
| 0.542018533 | -0.296542046 | 0.766816162 | 0.971808239 |
| 0.6362301 | -0.296502673 | 0.766846226 | 0.971808239 |
| 0.67030469 | -0.296497585 | 0.766850111 | 0.971808239 |

| | | | |
|---|---|---|---|
| 0.140001086 | 0.29648671 | 0.766858415 | 0.971808239 |
| 0.471252862 | -0.296478245 | 0.766864878 | 0.971808239 |
| 0.301721895 | -0.29641604 | 0.766912378 | 0.971808239 |
| 0.246332678 | -0.296379678 | 0.766940143 | 0.971808239 |
| 0.185133512 | 0.296316847 | 0.766988121 | 0.971808239 |
| 2.677599577 | 0.296307674 | 0.766995126 | 0.971808239 |
| 3.230641052 | 0.296221612 | 0.767060845 | 0.971808239 |
| 1.364051243 | 0.296217299 | 0.767064139 | 0.971808239 |
| 1.540256402 | -0.296145108 | 0.767119267 | 0.971808239 |
| 0.289398285 | -0.296138218 | 0.767124529 | 0.971808239 |
| 1.156598539 | 0.296061997 | 0.767182735 | 0.971808239 |
| 0.566206118 | 0.296055797 | 0.76718747 | 0.971808239 |
| 0.265985655 | -0.296048781 | 0.767192829 | 0.971808239 |
| 1.501118058 | 0.296004101 | 0.76722695 | 0.971808239 |
| 1.046740569 | -0.295979721 | 0.767245568 | 0.971808239 |
| 3.233984912 | -0.29597961 | 0.767245653 | 0.971808239 |
| 0.478536868 | 0.295883686 | 0.76731891 | 0.971808239 |
| 3.231760871 | 0.295806023 | 0.767378223 | 0.971808239 |
| 0.100637234 | -0.295791281 | 0.767389482 | 0.971808239 |
| 1.154715968 | -0.295763261 | 0.767410882 | 0.971808239 |
| 0.139131693 | 0.295733264 | 0.767433791 | 0.971808239 |
| 3.235081486 | 0.295729823 | 0.76743642 | 0.971808239 |
| 1.076506093 | -0.295645031 | 0.767501181 | 0.971808239 |
| 0.126928486 | -0.295636427 | 0.767507752 | 0.971808239 |
| 0.174182779 | 0.295625573 | 0.767516042 | 0.971808239 |
| 0.40626256 | -0.295603041 | 0.767533251 | 0.971808239 |
| 0.610523146 | 0.29558012 | 0.767550758 | 0.971808239 |
| 0.310346092 | 0.29557545 | 0.767554324 | 0.971808239 |
| 0.191659269 | 0.295553169 | 0.767571342 | 0.971808239 |
| 3.231097903 | -0.295547473 | 0.767575693 | 0.971808239 |
| 1.141289811 | 0.29554162 | 0.767580163 | 0.971808239 |
| 0.635991212 | -0.295517545 | 0.767598551 | 0.971808239 |
| 2.654626482 | -0.295500839 | 0.767611311 | 0.971808239 |
| 0.322616939 | 0.295445204 | 0.767653806 | 0.971808239 |
| 0.103165499 | -0.295426427 | 0.767668148 | 0.971808239 |
| 0.422604412 | 0.295425549 | 0.767668818 | 0.971808239 |
| 1.721788912 | -0.295368687 | 0.767712251 | 0.971808239 |
| 2.11279421 | 0.295357356 | 0.767720906 | 0.971808239 |
| 0.276982353 | -0.295304708 | 0.76776112 | 0.971808239 |
| 0.369443127 | -0.295085091 | 0.767928879 | 0.971808239 |
| 0.426862311 | 0.295074463 | 0.767936997 | 0.971808239 |
| 0.332699077 | -0.295067875 | 0.767942029 | 0.971808239 |
| 3.235836079 | -0.29506406 | 0.767944944 | 0.971808239 |
| 0.392812217 | -0.295059777 | 0.767948216 | 0.971808239 |
| 0.149920754 | -0.295058073 | 0.767949518 | 0.971808239 |

| | | | |
|---|---|---|---|
| 0.672236835 | -0.295013446 | 0.767983608 | 0.971808239 |
| 0.191357306 | 0.294982851 | 0.76800698 | 0.971808239 |
| 1.269169211 | 0.294969548 | 0.768017143 | 0.971808239 |
| 1.323917849 | 0.294959722 | 0.768024649 | 0.971808239 |
| 0.268017058 | -0.294951665 | 0.768030804 | 0.971808239 |
| 2.782994128 | -0.294930115 | 0.768047266 | 0.971808239 |
| 2.64901707 | 0.294896344 | 0.768073065 | 0.971808239 |
| 0.167537539 | 0.294893599 | 0.768075162 | 0.971808239 |
| 1.066418503 | 0.29482764 | 0.768125551 | 0.971808239 |
| 2.783619321 | 0.294814977 | 0.768135225 | 0.971808239 |
| 0.66021809 | 0.294769154 | 0.768170231 | 0.971808239 |
| 3.239149399 | 0.294731489 | 0.768199006 | 0.971808239 |
| 0.138141846 | -0.294712794 | 0.768213289 | 0.971808239 |
| 0.809109419 | -0.294695171 | 0.768226752 | 0.971808239 |
| 1.146929113 | -0.294690735 | 0.768230142 | 0.971808239 |
| 3.236922204 | -0.294661242 | 0.768252674 | 0.971808239 |
| 2.684161576 | -0.294637787 | 0.768270593 | 0.971808239 |
| 0.117022164 | 0.294599729 | 0.768299669 | 0.971808239 |
| 0.283244549 | -0.294502418 | 0.768374016 | 0.971808239 |
| 0.609372974 | -0.294464075 | 0.768403311 | 0.971808239 |
| 3.235133959 | -0.294415823 | 0.768440178 | 0.971808239 |
| 3.231052776 | -0.294414466 | 0.768441214 | 0.971808239 |
| 3.233498523 | 0.294413911 | 0.768441638 | 0.971808239 |
| 0.413789206 | -0.294401783 | 0.768450905 | 0.971808239 |
| 0.363052385 | 0.294394684 | 0.768456328 | 0.971808239 |
| 0.288649116 | 0.29436646 | 0.768477893 | 0.971808239 |
| 1.658917305 | 0.294340806 | 0.768497494 | 0.971808239 |
| 0.77082062 | 0.294339922 | 0.76849817 | 0.971808239 |
| 3.235842298 | -0.294282164 | 0.768542301 | 0.971808239 |
| 0.179366231 | -0.294278003 | 0.76854548 | 0.971808239 |
| 1.403525085 | 0.294243728 | 0.768571669 | 0.971811131 |
| 1.062293847 | 0.293951193 | 0.768795199 | 0.972045791 |
| 0.427048715 | -0.293938277 | 0.768805069 | 0.972045791 |
| 0.475749753 | 0.29387256 | 0.768855286 | 0.972070241 |
| 3.233882312 | 0.293806243 | 0.768905964 | 0.972070241 |
| 0.101704735 | -0.293795331 | 0.768914303 | 0.972070241 |
| 2.051890067 | 0.293754033 | 0.768945862 | 0.972070241 |
| 1.07577633 | -0.29365458 | 0.769021865 | 0.972070241 |
| 3.237839633 | 0.293649811 | 0.76902551 | 0.972070241 |
| 1.666464777 | 0.293641075 | 0.769032186 | 0.972070241 |
| 0.21045833 | 0.29359781 | 0.769065249 | 0.972070241 |
| 2.755033729 | 0.29356604 | 0.769089529 | 0.972070241 |
| 0.246701474 | -0.293539401 | 0.769109887 | 0.972070241 |
| 0.110222907 | 0.293520932 | 0.769124002 | 0.972070241 |
| 0.16555616 | 0.293508664 | 0.769133378 | 0.972070241 |

| | | | |
| --- | --- | --- | --- |
| 0.15523153 | 0.293485464 | 0.769151109 | 0.972070241 |
| 0.143797282 | -0.293433264 | 0.769191003 | 0.972070241 |
| 1.000205609 | -0.293421176 | 0.769200242 | 0.972070241 |
| 0.425785658 | 0.293412408 | 0.769206943 | 0.972070241 |
| 0.373087553 | -0.293323717 | 0.769274727 | 0.972074683 |
| 2.097671322 | 0.293321257 | 0.769276607 | 0.972074683 |
| 0.349916468 | -0.293214096 | 0.76935851 | 0.972074683 |
| 0.859837578 | 0.293191379 | 0.769375873 | 0.972074683 |
| 1.186407244 | -0.293167328 | 0.769394256 | 0.972074683 |
| 0.555041169 | 0.29316303 | 0.769397541 | 0.972074683 |
| 1.108722777 | 0.293139317 | 0.769415665 | 0.972074683 |
| 0.522501163 | 0.293104296 | 0.769442433 | 0.972074683 |
| 0.84693487 | -0.293075498 | 0.769464444 | 0.972074683 |
| 0.423902484 | 0.293016428 | 0.769509595 | 0.972074683 |
| 0.424541568 | -0.29299463 | 0.769526257 | 0.972074683 |
| 3.237015783 | 0.29296861 | 0.769546145 | 0.972074683 |
| 0.271544911 | 0.29295565 | 0.769556051 | 0.972074683 |
| 2.709831979 | -0.292954652 | 0.769556814 | 0.972074683 |
| 0.231776657 | 0.292938597 | 0.769569086 | 0.972074683 |
| 0.790661927 | -0.292879721 | 0.76961409 | 0.972085662 |
| 0.642930075 | 0.292841749 | 0.769643115 | 0.972085662 |
| 1.099875392 | -0.29283339 | 0.769649505 | 0.972085662 |
| 1.642020711 | 0.292752993 | 0.769710961 | 0.972102933 |
| 0.425491883 | 0.292752946 | 0.769710997 | 0.972102933 |
| 0.265150324 | 0.292573186 | 0.769848412 | 0.972206671 |
| 1.589859678 | -0.292557224 | 0.769860614 | 0.972206671 |
| 0.173804972 | -0.292551654 | 0.769864872 | 0.972206671 |
| 0.305609362 | -0.292488887 | 0.769912856 | 0.972232048 |
| 0.177110308 | -0.292399383 | 0.76998128 | 0.972232048 |
| 0.633860601 | 0.292375913 | 0.769999223 | 0.972232048 |
| 0.333791947 | 0.292205826 | 0.770129257 | 0.972232048 |
| 0.541604707 | 0.29219975 | 0.770133903 | 0.972232048 |
| 0.425980822 | 0.292163257 | 0.770161803 | 0.972232048 |
| 0.604496721 | 0.292121443 | 0.770193772 | 0.972232048 |
| 0.13119351 | 0.292117784 | 0.77019657 | 0.972232048 |
| 1.285786197 | -0.29210424 | 0.770206925 | 0.972232048 |
| 1.148948846 | -0.292090761 | 0.77021723 | 0.972232048 |
| 0.357236992 | -0.292087887 | 0.770219428 | 0.972232048 |
| 1.247216332 | 0.292061923 | 0.770239279 | 0.972232048 |
| 0.652996363 | 0.292058224 | 0.770242107 | 0.972232048 |
| 2.617291643 | 0.292041467 | 0.770254919 | 0.972232048 |
| 1.548127451 | 0.292010578 | 0.770278536 | 0.972232048 |
| 2.033077238 | 0.291917001 | 0.770350085 | 0.972232048 |
| 0.287624961 | -0.291907633 | 0.770357247 | 0.972232048 |
| 0.158035169 | -0.29190571 | 0.770358717 | 0.972232048 |

| | | | |
|---|---|---|---|
| 1.654617505 | -0.291888542 | 0.770371845 | 0.972232048 |
| 0.287631869 | 0.291887648 | 0.770372528 | 0.972232048 |
| 0.240352692 | 0.291868552 | 0.770387129 | 0.972232048 |
| 3.23947916 | 0.291808504 | 0.770433043 | 0.972259813 |
| 0.804637716 | -0.291680056 | 0.770531259 | 0.972313168 |
| 0.122730821 | -0.29167771 | 0.770533053 | 0.972313168 |
| 0.157068533 | -0.291628208 | 0.770570906 | 0.972313168 |
| 1.184250919 | -0.291575422 | 0.77061127 | 0.972313168 |
| 3.232224833 | -0.291545217 | 0.770634367 | 0.972313168 |
| 0.106315569 | 0.291539019 | 0.770639106 | 0.972313168 |
| 0.238782062 | 0.29150632 | 0.770664111 | 0.972313168 |
| 2.114827166 | 0.291503016 | 0.770666638 | 0.972313168 |
| 0.268302619 | -0.291413425 | 0.770735149 | 0.972344519 |
| 0.478687109 | 0.291402797 | 0.770743276 | 0.972344519 |
| 0.486565831 | 0.291354861 | 0.770779933 | 0.972344519 |
| 1.603025951 | 0.291345427 | 0.770787148 | 0.972344519 |
| 0.233982645 | -0.291279928 | 0.770837237 | 0.972377537 |
| 3.231658676 | 0.291177809 | 0.770915334 | 0.972434373 |
| 0.623732895 | 0.291138947 | 0.770945054 | 0.972434373 |
| 0.576738998 | 0.291045187 | 0.771016761 | 0.972434373 |
| 0.616668701 | -0.291029373 | 0.771028855 | 0.972434373 |
| 0.598579413 | -0.291026958 | 0.771030702 | 0.972434373 |
| 0.156951431 | 0.290938296 | 0.771098512 | 0.972434373 |
| 0.156951431 | 0.290938296 | 0.771098512 | 0.972434373 |
| 0.156951431 | 0.290938296 | 0.771098512 | 0.972434373 |
| 0.247617535 | -0.29093821 | 0.771098578 | 0.972434373 |
| 2.049291566 | -0.290908281 | 0.771121467 | 0.972434373 |
| 0.779344321 | -0.290855183 | 0.771162079 | 0.972455425 |
| 0.210101178 | 0.290818701 | 0.771189982 | 0.97246045 |
| 1.188311085 | -0.290722454 | 0.771263597 | 0.972523011 |
| 0.243568273 | -0.29069129 | 0.771287434 | 0.972523011 |
| 0.28569049 | 0.290614082 | 0.771346489 | 0.972567312 |
| 1.665238107 | -0.290581915 | 0.771371093 | 0.972568174 |
| 0.101198671 | -0.290536661 | 0.771405708 | 0.972581658 |
| 0.262549634 | 0.290447588 | 0.771473842 | 0.972589818 |
| 3.234018633 | 0.290434381 | 0.771483944 | 0.972589818 |
| 3.234018633 | 0.290434381 | 0.771483944 | 0.972589818 |
| 0.247946945 | -0.290271494 | 0.771608545 | 0.972601784 |
| 1.101662086 | 0.290198716 | 0.771664218 | 0.972601784 |
| 1.070482801 | -0.290179198 | 0.77167915 | 0.972601784 |
| 1.070482801 | -0.290179198 | 0.77167915 | 0.972601784 |
| 0.32412069 | 0.290171882 | 0.771684746 | 0.972601784 |
| 0.47974035 | -0.290165175 | 0.771689877 | 0.972601784 |
| 0.21721102 | -0.290156523 | 0.771696495 | 0.972601784 |
| 0.123381794 | -0.290102447 | 0.771737864 | 0.972601784 |

| | | | |
| --- | --- | --- | --- |
| 1.585922126 | 0.290053909 | 0.771774996 | 0.972601784 |
| 2.708137416 | 0.290037114 | 0.771787844 | 0.972601784 |
| 2.702738126 | -0.290012907 | 0.771806364 | 0.972601784 |
| 2.056675397 | -0.289994115 | 0.77182074 | 0.972601784 |
| 0.780338626 | -0.289943239 | 0.771859662 | 0.972601784 |
| 2.030868345 | 0.289941145 | 0.771861264 | 0.972601784 |
| 3.227765155 | -0.289928666 | 0.77187081 | 0.972601784 |
| 3.238330111 | 0.289921647 | 0.771876181 | 0.972601784 |
| 0.191254555 | -0.289848931 | 0.771931812 | 0.972641739 |
| 0.758708225 | 0.289722851 | 0.772028273 | 0.972733135 |
| 0.270851097 | -0.289668316 | 0.772069997 | 0.972734714 |
| 0.168891551 | 0.289658672 | 0.772077376 | 0.972734714 |
| 0.18062928 | 0.289475533 | 0.772217501 | 0.972811826 |
| 2.148352877 | -0.289429714 | 0.772252559 | 0.972811826 |
| 3.233970694 | -0.289411827 | 0.772266246 | 0.972811826 |
| 1.495089294 | 0.289407668 | 0.772269428 | 0.972811826 |
| 0.25466743 | 0.289327134 | 0.77233105 | 0.972811826 |
| 0.167540912 | -0.289318734 | 0.772337477 | 0.972811826 |
| 0.844848243 | 0.289299196 | 0.772352427 | 0.972811826 |
| 0.124391538 | -0.289297072 | 0.772354053 | 0.972811826 |
| 3.23293398 | -0.289254304 | 0.772386779 | 0.972811826 |
| 1.210857265 | 0.289225626 | 0.772408723 | 0.972811826 |
| 1.636813366 | -0.289204775 | 0.772424678 | 0.972811826 |
| 0.167019114 | -0.289203437 | 0.772425702 | 0.972811826 |
| 0.146466953 | 0.289104714 | 0.772501246 | 0.972849492 |
| 0.73511235 | -0.289094066 | 0.772509394 | 0.972849492 |
| 1.614708995 | -0.289050331 | 0.772542862 | 0.972849492 |
| 0.201144195 | -0.289039279 | 0.77255132 | 0.972849492 |
| 0.363760781 | -0.288956536 | 0.772614638 | 0.97289225 |
| 3.235866808 | 0.288932371 | 0.772633131 | 0.97289225 |
| 0.233153375 | -0.288858271 | 0.772689838 | 0.972909852 |
| 1.529827323 | -0.288851567 | 0.772694969 | 0.972909852 |
| 0.143928055 | -0.288765519 | 0.77276082 | 0.972962636 |
| 0.545656616 | 0.288681476 | 0.77282514 | 0.973013487 |
| 2.718979709 | -0.288638187 | 0.77285827 | 0.973025067 |
| 0.50364524 | 0.288585896 | 0.77289829 | 0.973045322 |
| 2.675071396 | -0.288519559 | 0.772949061 | 0.973074921 |
| 2.143798158 | -0.28847535 | 0.772982896 | 0.973074921 |
| 0.237636391 | 0.288461366 | 0.7729936 | 0.973074921 |
| 0.642945688 | -0.28842356 | 0.773022535 | 0.97307926 |
| 0.666997466 | -0.288328013 | 0.773095666 | 0.97307926 |
| 0.12943899 | -0.288303604 | 0.773114348 | 0.97307926 |
| 0.607137039 | -0.288303033 | 0.773114785 | 0.97307926 |
| 3.238444293 | -0.288300515 | 0.773116713 | 0.97307926 |
| 0.807638339 | 0.288255168 | 0.773151422 | 0.973092822 |

| | | | |
|---|---|---|---|
| 0.263271524 | 0.288195361 | 0.773197199 | 0.973114227 |
| 1.604887456 | 0.288140547 | 0.773239156 | 0.973114227 |
| 0.294579052 | 0.288139143 | 0.773240231 | 0.973114227 |
| 0.417655284 | 0.288069138 | 0.773293816 | 0.9731307 |
| 0.462724494 | 0.288013729 | 0.773336229 | 0.9731307 |
| 0.147959145 | -0.287970263 | 0.773369502 | 0.9731307 |
| 0.264620587 | -0.287968372 | 0.773370949 | 0.9731307 |
| 0.336120092 | -0.2879657 | 0.773372994 | 0.9731307 |
| 0.093735435 | 0.287917912 | 0.773409576 | 0.973138833 |
| 0.149983034 | 0.287894723 | 0.773427327 | 0.973138833 |
| 2.651220705 | -0.287826352 | 0.773479665 | 0.97317457 |
| 0.325531329 | -0.287677135 | 0.773593894 | 0.973272145 |
| 0.125379046 | -0.287652886 | 0.773612458 | 0.973272145 |
| 1.08164608 | 0.287631236 | 0.773629032 | 0.973272145 |
| 3.233958318 | -0.287587147 | 0.773662785 | 0.973279512 |
| 0.130413088 | 0.287561049 | 0.773682764 | 0.973279512 |
| 0.126489622 | -0.287427223 | 0.773785219 | 0.9732992 |
| 0.186141557 | 0.287354896 | 0.773840593 | 0.9732992 |
| 0.060533291 | 0.287346807 | 0.773846786 | 0.9732992 |
| 0.25646039 | 0.287326628 | 0.773862236 | 0.9732992 |
| 2.715330263 | -0.287295272 | 0.773886243 | 0.9732992 |
| 0.085982828 | 0.287286098 | 0.773893266 | 0.9732992 |
| 2.705385132 | -0.287234091 | 0.773933085 | 0.9732992 |
| 0.279693028 | 0.287167998 | 0.773983689 | 0.9732992 |
| 2.075819328 | 0.287131109 | 0.774011933 | 0.9732992 |
| 0.398874588 | -0.28702076 | 0.774096425 | 0.9732992 |
| 0.122114603 | 0.286997216 | 0.774114452 | 0.9732992 |
| 1.121188456 | 0.286978945 | 0.774128442 | 0.9732992 |
| 2.742552577 | 0.286973312 | 0.774132755 | 0.9732992 |
| 0.157230285 | 0.286949511 | 0.77415098 | 0.9732992 |
| 0.215481674 | 0.286904786 | 0.774185226 | 0.9732992 |
| 1.698851794 | -0.286902928 | 0.774186648 | 0.9732992 |
| 1.684030758 | -0.286841627 | 0.774233588 | 0.9732992 |
| 0.221777107 | -0.286831778 | 0.774241129 | 0.9732992 |
| 2.73336031 | 0.286781361 | 0.774279735 | 0.9732992 |
| 0.591407469 | -0.286762721 | 0.774294009 | 0.9732992 |
| 0.603333128 | 0.286762699 | 0.774294026 | 0.9732992 |
| 0.192218518 | -0.286759365 | 0.774296579 | 0.9732992 |
| 2.077149777 | 0.286740659 | 0.774310903 | 0.9732992 |
| 1.610025978 | -0.286722131 | 0.77432509 | 0.9732992 |
| 2.083698489 | 0.286714628 | 0.774330836 | 0.9732992 |
| 0.783654786 | 0.286653557 | 0.774377602 | 0.9732992 |
| 0.16631235 | 0.286585958 | 0.774429367 | 0.9732992 |
| 0.158819889 | 0.286515464 | 0.774483351 | 0.9732992 |
| 0.185385365 | -0.286496723 | 0.774497703 | 0.9732992 |

| | | | |
| --- | --- | --- | --- |
| 1.104326093 | 0.286474143 | 0.774514995 | 0.9732992 |
| 0.34527639 | 0.286393819 | 0.774576508 | 0.9732992 |
| 3.233078712 | -0.286392304 | 0.774577669 | 0.9732992 |
| 0.475197581 | 0.286362642 | 0.774600385 | 0.9732992 |
| 2.111350976 | 0.286358874 | 0.77460327 | 0.9732992 |
| 1.11406609 | 0.286321415 | 0.774631958 | 0.9732992 |
| 0.609795632 | 0.286265586 | 0.774674714 | 0.9732992 |
| 1.643901989 | 0.286229472 | 0.774702372 | 0.9732992 |
| 3.240007282 | -0.286156992 | 0.774757882 | 0.9732992 |
| 2.101760478 | -0.286154849 | 0.774759524 | 0.9732992 |
| 0.42589259 | 0.286106258 | 0.774796739 | 0.9732992 |
| 1.232167338 | 0.28608258 | 0.774814873 | 0.9732992 |
| 0.103660714 | 0.286080991 | 0.77481609 | 0.9732992 |
| 0.249611777 | -0.286078771 | 0.774817791 | 0.9732992 |
| 0.99257994 | 0.286034385 | 0.774851786 | 0.9732992 |
| 0.494992862 | 0.286025902 | 0.774858283 | 0.9732992 |
| 0.707037533 | -0.28601862 | 0.77486386 | 0.9732992 |
| 0.48797557 | -0.286018463 | 0.774863981 | 0.9732992 |
| 0.433635806 | -0.286011953 | 0.774868966 | 0.9732992 |
| 2.092363468 | -0.285989947 | 0.774885821 | 0.9732992 |
| 0.214878796 | -0.285977401 | 0.77489543 | 0.9732992 |
| 2.718881622 | -0.285893331 | 0.774959822 | 0.9732992 |
| 0.182862186 | -0.285843125 | 0.774998276 | 0.9732992 |
| 0.720516917 | -0.285842923 | 0.774998432 | 0.9732992 |
| 2.100749474 | -0.285790978 | 0.775038219 | 0.9732992 |
| 2.100749474 | -0.285790978 | 0.775038219 | 0.9732992 |
| 0.308846795 | -0.285773178 | 0.775051852 | 0.9732992 |
| 0.449905478 | 0.285692749 | 0.775113459 | 0.9732992 |
| 2.076998866 | -0.285613142 | 0.775174437 | 0.9732992 |
| 3.234233792 | -0.285579864 | 0.775199928 | 0.9732992 |
| 1.165905051 | -0.285576324 | 0.775202639 | 0.9732992 |
| 3.237319624 | -0.285576259 | 0.775202689 | 0.9732992 |
| 2.088646279 | -0.285533542 | 0.77523541 | 0.9732992 |
| 1.697674959 | 0.285513235 | 0.775250966 | 0.9732992 |
| 1.52050339 | 0.285481488 | 0.775275285 | 0.9732992 |
| 0.675939122 | -0.285467666 | 0.775285873 | 0.9732992 |
| 0.573466099 | -0.285430587 | 0.775314277 | 0.9732992 |
| 0.654723386 | 0.285383051 | 0.775350691 | 0.9732992 |
| 0.276739597 | -0.285289203 | 0.775422584 | 0.9732992 |
| 0.270418648 | -0.285213364 | 0.775480683 | 0.9732992 |
| 0.168239566 | -0.285198074 | 0.775492396 | 0.9732992 |
| 1.17095781 | 0.285184213 | 0.775503014 | 0.9732992 |
| 0.283047323 | -0.285141052 | 0.77553608 | 0.9732992 |
| 0.241674643 | 0.285050709 | 0.775605292 | 0.9732992 |
| 1.087436344 | 0.285017941 | 0.775630397 | 0.9732992 |

| | | | |
|---|---|---|---|
| 0.138575714 | 0.285004825 | 0.775640445 | 0.9732992 |
| 0.198713217 | -0.284915731 | 0.775708704 | 0.9732992 |
| 1.645784214 | 0.28484913 | 0.77575973 | 0.9732992 |
| 2.051412823 | -0.284840613 | 0.775766256 | 0.9732992 |
| 0.680732062 | -0.284817131 | 0.775784247 | 0.9732992 |
| 3.228059331 | 0.284809987 | 0.775789721 | 0.9732992 |
| 0.077895801 | -0.284802998 | 0.775795075 | 0.9732992 |
| 0.245557885 | -0.284798933 | 0.77579819 | 0.9732992 |
| 0.621899433 | 0.284733844 | 0.775848059 | 0.9732992 |
| 0.608970471 | -0.28466687 | 0.775899375 | 0.9732992 |
| 0.64940231 | -0.28466608 | 0.77589998 | 0.9732992 |
| 1.606266635 | -0.284658438 | 0.775905835 | 0.9732992 |
| 0.348885045 | -0.284598883 | 0.775951467 | 0.9732992 |
| 0.155017873 | -0.284580193 | 0.775965788 | 0.9732992 |
| 1.645170475 | -0.284578439 | 0.775967131 | 0.9732992 |
| 1.250807599 | 0.284568392 | 0.77597483 | 0.9732992 |
| 2.671737933 | 0.284563923 | 0.775978254 | 0.9732992 |
| 3.2356604 | -0.284558033 | 0.775982767 | 0.9732992 |
| 0.455735962 | 0.284551785 | 0.775987555 | 0.9732992 |
| 0.404838947 | -0.284507413 | 0.776021554 | 0.9732992 |
| 0.339586485 | 0.284504949 | 0.776023442 | 0.9732992 |
| 0.284365584 | -0.28446098 | 0.776057133 | 0.9732992 |
| 0.37793849 | -0.284457925 | 0.776059474 | 0.9732992 |
| 0.390506352 | 0.284445815 | 0.776068753 | 0.9732992 |
| 0.519881209 | 0.284436967 | 0.776075533 | 0.9732992 |
| 2.127874723 | -0.284403854 | 0.776100906 | 0.9732992 |
| 1.591839465 | -0.284351956 | 0.776140673 | 0.9732992 |
| 1.034058445 | 0.284322249 | 0.776163437 | 0.9732992 |
| 1.615457858 | -0.284321385 | 0.776164099 | 0.9732992 |
| 3.233311254 | -0.284282249 | 0.776194088 | 0.973306786 |
| 1.930580565 | -0.284196091 | 0.776260111 | 0.973359555 |
| 0.620809536 | 0.284125251 | 0.776314397 | 0.973393123 |
| 0.781510096 | 0.284098674 | 0.776334763 | 0.973393123 |
| 2.697531073 | -0.284026438 | 0.77639012 | 0.973432512 |
| 0.496769941 | 0.283989394 | 0.776418508 | 0.973438087 |
| 0.55677902 | -0.283838309 | 0.776534295 | 0.973539942 |
| 0.161272073 | 0.283785067 | 0.776575099 | 0.973539942 |
| 1.699941415 | -0.283769568 | 0.776586977 | 0.973539942 |
| 3.236319451 | -0.283758412 | 0.776595527 | 0.973539942 |
| 0.208353877 | 0.283691416 | 0.776646874 | 0.973550763 |
| 3.236593328 | -0.283674166 | 0.776660094 | 0.973550763 |
| 1.049173667 | 0.283653421 | 0.776675994 | 0.973550763 |
| 0.238324836 | -0.283618307 | 0.776702906 | 0.973553309 |
| 2.119798845 | -0.283588286 | 0.776725915 | 0.973553309 |
| 0.370041548 | -0.283455423 | 0.776827748 | 0.973622978 |

| | | | |
|---|---|---|---|
| 0.37750793 | -0.283388978 | 0.776878677 | 0.973622978 |
| 2.709335929 | 0.283369701 | 0.776893452 | 0.973622978 |
| 0.217690295 | 0.2832694 | 0.776970332 | 0.973622978 |
| 0.727602362 | -0.283225822 | 0.777003735 | 0.973622978 |
| 1.641906114 | 0.283210464 | 0.777015507 | 0.973622978 |
| 0.74682112 | 0.283203192 | 0.777021082 | 0.973622978 |
| 0.139237667 | 0.28312009 | 0.777084782 | 0.973622978 |
| 3.232650308 | 0.283093027 | 0.777105527 | 0.973622978 |
| 0.166526935 | 0.283072697 | 0.77712111 | 0.973622978 |
| 0.340127619 | -0.283068259 | 0.777124512 | 0.973622978 |
| 0.829598722 | -0.283057888 | 0.777132463 | 0.973622978 |
| 0.154310065 | 0.283044194 | 0.77714296 | 0.973622978 |
| 0.384308893 | 0.283037734 | 0.777147912 | 0.973622978 |
| 0.103535572 | -0.283027429 | 0.777155811 | 0.973622978 |
| 0.49819808 | 0.282961933 | 0.777206018 | 0.973622978 |
| 0.342568719 | -0.282926492 | 0.777233186 | 0.973622978 |
| 0.793117078 | 0.282924671 | 0.777234582 | 0.973622978 |
| 0.29911975 | -0.28292219 | 0.777236484 | 0.973622978 |
| 0.230190936 | 0.282827083 | 0.777309392 | 0.973633085 |
| 0.207678264 | 0.282771821 | 0.777351757 | 0.973633085 |
| 0.44176387 | -0.282766131 | 0.777356119 | 0.973633085 |
| 0.544466023 | 0.282703235 | 0.777404336 | 0.973633085 |
| 0.278371468 | 0.282629415 | 0.777460929 | 0.973633085 |
| 1.661358576 | -0.282607565 | 0.777477681 | 0.973633085 |
| 0.128925035 | -0.282488369 | 0.777569064 | 0.973633085 |
| 0.176497854 | 0.282470037 | 0.777583119 | 0.973633085 |
| 3.240051052 | 0.282445377 | 0.777602025 | 0.973633085 |
| 0.131969061 | -0.282344758 | 0.777679169 | 0.973633085 |
| 0.316376659 | -0.282328099 | 0.777691942 | 0.973633085 |
| 0.107984551 | -0.282263956 | 0.777741121 | 0.973633085 |
| 0.615530533 | 0.282254054 | 0.777748713 | 0.973633085 |
| 0.791799206 | -0.282235732 | 0.777762761 | 0.973633085 |
| 1.200942404 | -0.282189651 | 0.777798093 | 0.973633085 |
| 0.207279246 | -0.282172706 | 0.777811086 | 0.973633085 |
| 0.567459799 | -0.282167914 | 0.77781476 | 0.973633085 |
| 0.085123729 | 0.282139351 | 0.777836661 | 0.973633085 |
| 2.669271989 | -0.282125576 | 0.777847223 | 0.973633085 |
| 1.625100863 | 0.282117408 | 0.777853485 | 0.973633085 |
| 0.172326565 | -0.28210872 | 0.777860147 | 0.973633085 |
| 0.519254127 | 0.281934677 | 0.777993599 | 0.973633085 |
| 0.315635339 | -0.281909508 | 0.778012899 | 0.973633085 |
| 1.633197844 | -0.281859791 | 0.778051022 | 0.973633085 |
| 0.241375666 | -0.281818967 | 0.778082326 | 0.973633085 |
| 3.227611165 | 0.281767878 | 0.778121503 | 0.973633085 |
| 0.525198519 | -0.28176683 | 0.778122306 | 0.973633085 |

| | | | |
|---|---|---|---|
| 0.102332247 | -0.281739084 | 0.778143584 | 0.973633085 |
| 0.536482728 | 0.281664118 | 0.778201071 | 0.973633085 |
| 0.153239626 | -0.281639619 | 0.778219858 | 0.973633085 |
| 0.225212512 | 0.281632793 | 0.778225092 | 0.973633085 |
| 1.215325356 | 0.281625273 | 0.778230859 | 0.973633085 |
| 0.789446259 | 0.281610756 | 0.778241992 | 0.973633085 |
| 2.104136393 | 0.281609184 | 0.778243198 | 0.973633085 |
| 3.235099323 | 0.281581059 | 0.778264766 | 0.973633085 |
| 0.321892805 | 0.281557191 | 0.77828307 | 0.973633085 |
| 0.052248716 | 0.281524187 | 0.77830838 | 0.973633085 |
| 1.041615316 | -0.281522091 | 0.778309987 | 0.973633085 |
| 1.599528658 | -0.281510506 | 0.778318871 | 0.973633085 |
| 2.168204436 | -0.281508102 | 0.778320715 | 0.973633085 |
| 1.144089344 | 0.281422062 | 0.778386699 | 0.973633085 |
| 2.10748075 | 0.281397823 | 0.778405287 | 0.973633085 |
| 3.229612438 | 0.281353949 | 0.778438936 | 0.973633085 |
| 0.403246094 | -0.281345573 | 0.778445359 | 0.973633085 |
| 0.403246094 | -0.281345573 | 0.778445359 | 0.973633085 |
| 0.647249846 | 0.281325458 | 0.778460786 | 0.973633085 |
| 1.591113871 | 0.281284336 | 0.778492324 | 0.973633085 |
| 1.591113871 | 0.281284336 | 0.778492324 | 0.973633085 |
| 1.591113871 | 0.281284336 | 0.778492324 | 0.973633085 |
| 0.181956517 | -0.281279111 | 0.778496331 | 0.973633085 |
| 0.710810054 | 0.281236789 | 0.77852879 | 0.973633085 |
| 0.507567212 | 0.281217337 | 0.778543708 | 0.973633085 |
| 1.113106898 | -0.281213813 | 0.778546411 | 0.973633085 |
| 0.497429541 | 0.281197253 | 0.778559112 | 0.973633085 |
| 0.170270902 | 0.281179513 | 0.778572717 | 0.973633085 |
| 1.651315047 | 0.281162742 | 0.77858558 | 0.973633085 |
| 1.676432051 | -0.281080317 | 0.778648797 | 0.973675723 |
| 0.439889371 | -0.281036667 | 0.778682276 | 0.973675723 |
| 0.151256059 | 0.281024616 | 0.77869152 | 0.973675723 |
| 0.569468799 | -0.280911734 | 0.7787781 | 0.973740709 |
| 3.232855336 | 0.280894407 | 0.778791391 | 0.973740709 |
| 0.130446937 | -0.28083483 | 0.778837088 | 0.973754854 |
| 0.496776165 | 0.280817209 | 0.778850604 | 0.973754854 |
| 0.620217772 | -0.280728265 | 0.778918828 | 0.973782944 |
| 2.709658357 | 0.280725469 | 0.778920972 | 0.973782944 |
| 3.231992071 | -0.280620065 | 0.779001825 | 0.973827955 |
| 2.1557486 | -0.280616082 | 0.77900488 | 0.973827955 |
| 3.235364496 | -0.280536273 | 0.7790661 | 0.973853049 |
| 0.337272418 | -0.280527463 | 0.779072858 | 0.973853049 |
| 1.189226254 | 0.280478553 | 0.779110378 | 0.973862941 |
| 0.189016161 | -0.280413041 | 0.779160633 | 0.973862941 |
| 2.043566148 | -0.280401992 | 0.779169109 | 0.973862941 |

| | | | |
|---|---|---|---|
| 0.169665246 | -0.280369742 | 0.779193849 | 0.973862941 |
| 0.550920884 | -0.280361027 | 0.779200535 | 0.973862941 |
| 3.233303824 | 0.280195206 | 0.779327744 | 0.973979327 |
| 2.694488392 | 0.280177188 | 0.779341567 | 0.973979327 |
| 0.395223813 | 0.280064888 | 0.779427723 | 0.974057059 |
| 0.230892444 | 0.280008028 | 0.779471345 | 0.974081634 |
| 1.693351966 | 0.279955802 | 0.779511414 | 0.974101767 |
| 1.244629782 | 0.279874384 | 0.779573881 | 0.974149886 |
| 0.211212374 | -0.279757748 | 0.77966337 | 0.974205681 |
| 1.229440811 | -0.279740268 | 0.779676782 | 0.974205681 |
| 0.358933109 | 0.27970166 | 0.779706404 | 0.974205681 |
| 3.234083021 | 0.279640613 | 0.779753245 | 0.974205681 |
| 2.719986451 | -0.279603544 | 0.779781688 | 0.974205681 |
| 0.380669594 | -0.279603491 | 0.779781729 | 0.974205681 |
| 0.305127001 | 0.279558685 | 0.779816109 | 0.974205681 |
| 1.133351089 | 0.27955629 | 0.779817946 | 0.974205681 |
| 0.189971248 | -0.279535133 | 0.77983418 | 0.974205681 |
| 0.895724767 | 0.279435226 | 0.779910841 | 0.974217738 |
| 0.68997521 | 0.279394036 | 0.779942448 | 0.974217738 |
| 2.718776847 | 0.279360365 | 0.779968285 | 0.974217738 |
| 0.638584157 | -0.279349101 | 0.779976928 | 0.974217738 |
| 0.27554638 | -0.279271123 | 0.780036765 | 0.974217738 |
| 2.639521716 | -0.279262248 | 0.780043576 | 0.974217738 |
| 0.492746885 | 0.279246891 | 0.78005536 | 0.974217738 |
| 3.236395669 | 0.279238201 | 0.780062029 | 0.974217738 |
| 0.792994453 | -0.279196286 | 0.780094194 | 0.974217738 |
| 0.93628803 | -0.279143724 | 0.78013453 | 0.974217738 |
| 1.614593566 | 0.279129012 | 0.780145819 | 0.974217738 |
| 0.474282271 | 0.279098568 | 0.780169182 | 0.974217738 |
| 2.091527197 | 0.279057504 | 0.780200695 | 0.974217738 |
| 0.223060506 | 0.279054194 | 0.780203235 | 0.974217738 |
| 1.226763581 | 0.279054174 | 0.780203251 | 0.974217738 |
| 0.134080916 | 0.279018537 | 0.780230599 | 0.974221967 |
| 0.282153849 | -0.278948242 | 0.780284545 | 0.974233514 |
| 2.146602611 | -0.278937976 | 0.780292424 | 0.974233514 |
| 0.348512679 | -0.278882248 | 0.780335192 | 0.974233514 |
| 1.245666602 | -0.278881595 | 0.780335694 | 0.974233514 |
| 0.507671382 | 0.278778726 | 0.780414641 | 0.974243327 |
| 0.605729068 | -0.278767373 | 0.780423355 | 0.974243327 |
| 0.263270088 | 0.27876494 | 0.780425222 | 0.974243327 |
| 1.11302056 | -0.278734194 | 0.780448819 | 0.974243327 |
| 0.356597032 | -0.278671487 | 0.780496946 | 0.974243327 |
| 0.452572617 | -0.278647796 | 0.780515129 | 0.974243327 |
| 0.4013325 | 0.278628636 | 0.780529834 | 0.974243327 |
| 0.439378949 | 0.278578108 | 0.780568615 | 0.974243327 |

| | | | |
|---|---|---|---|
| 2.121701971 | -0.278571812 | 0.780573447 | 0.974243327 |
| 2.200042937 | -0.278559141 | 0.780583172 | 0.974243327 |
| 2.740703484 | 0.278526807 | 0.78060799 | 0.974244395 |
| 3.231588181 | -0.278352702 | 0.780741624 | 0.97435462 |
| 0.113811968 | -0.278349298 | 0.780744236 | 0.97435462 |
| 1.653566019 | -0.278260792 | 0.780812171 | 0.974384941 |
| 0.391033535 | -0.278214569 | 0.780847652 | 0.974384941 |
| 0.161117354 | 0.278202746 | 0.780856727 | 0.974384941 |
| 0.150008018 | -0.278192758 | 0.780864394 | 0.974384941 |
| 2.15786255 | -0.278059725 | 0.780966512 | 0.974482459 |
| 2.75202414 | 0.277953577 | 0.781047995 | 0.974522417 |
| 3.238478997 | 0.277942033 | 0.781056857 | 0.974522417 |
| 0.657381847 | -0.277906008 | 0.781084511 | 0.974522417 |
| 2.108411995 | 0.277893114 | 0.78109441 | 0.974522417 |
| 0.081225263 | 0.277799269 | 0.781166453 | 0.974553182 |
| 2.094137132 | 0.277798546 | 0.781167007 | 0.974553182 |
| 1.606474461 | 0.277733044 | 0.781217293 | 0.974586011 |
| 0.305306994 | 0.277582986 | 0.781332495 | 0.974699821 |
| 0.376637835 | 0.277525282 | 0.781376796 | 0.974708038 |
| 1.185068575 | 0.277496888 | 0.781398595 | 0.974708038 |
| 1.639304139 | -0.277480729 | 0.781411001 | 0.974708038 |
| 1.672794465 | 0.277434125 | 0.781446782 | 0.974720863 |
| 0.491513202 | -0.277397495 | 0.781474905 | 0.974720863 |
| 0.364456499 | -0.277373661 | 0.781493204 | 0.974720863 |
| 0.181692839 | -0.277334175 | 0.781523521 | 0.974721584 |
| 0.118135231 | 0.277310458 | 0.78154173 | 0.974721584 |
| 2.060163371 | -0.277242192 | 0.781594144 | 0.974757054 |
| 0.364024115 | -0.277204607 | 0.781623003 | 0.974763145 |
| 2.087418021 | -0.277089338 | 0.781711509 | 0.974805038 |
| 3.02826126 | -0.276988313 | 0.78178908 | 0.974805038 |
| 0.185311983 | -0.276972718 | 0.781801055 | 0.974805038 |
| 2.111091927 | -0.276947286 | 0.781820583 | 0.974805038 |
| 1.464205646 | 0.276897962 | 0.781858457 | 0.974805038 |
| 1.464205646 | 0.276897962 | 0.781858457 | 0.974805038 |
| 1.464205646 | 0.276897962 | 0.781858457 | 0.974805038 |
| 1.592834224 | -0.276871057 | 0.781879117 | 0.974805038 |
| 0.348065254 | 0.276772742 | 0.781954613 | 0.974805038 |
| 0.63396672 | -0.276753107 | 0.78196969 | 0.974805038 |
| 0.476061799 | -0.276751015 | 0.781971297 | 0.974805038 |
| 1.158206603 | 0.276726574 | 0.781990065 | 0.974805038 |
| 0.450419728 | -0.276697862 | 0.782012113 | 0.974805038 |
| 2.06212855 | -0.276686388 | 0.782020925 | 0.974805038 |
| 0.530626362 | 0.276678058 | 0.782027321 | 0.974805038 |
| 0.145379933 | 0.276649424 | 0.78204931 | 0.974805038 |
| 2.682792851 | -0.276603278 | 0.782084747 | 0.974805038 |

| | | | |
|---|---|---|---|
| 0.168504056 | -0.276598836 | 0.782088158 | 0.974805038 |
| 3.230893198 | 0.2765429 | 0.782131115 | 0.974822702 |
| 0.582688718 | 0.27651794 | 0.782150283 | 0.974822702 |
| 1.668917289 | -0.276395868 | 0.78224403 | 0.974846667 |
| 2.098560988 | -0.276392889 | 0.782246318 | 0.974846667 |
| 2.84778279 | -0.276349486 | 0.78227965 | 0.974846667 |
| 3.240120852 | -0.276333004 | 0.782292309 | 0.974846667 |
| 2.769426686 | -0.276289101 | 0.782326026 | 0.974846667 |
| 1.623619424 | -0.276255825 | 0.782351583 | 0.974846667 |
| 0.377238098 | -0.276238991 | 0.782364511 | 0.974846667 |
| 2.165992269 | 0.276211096 | 0.782385935 | 0.974846667 |
| 0.227726305 | -0.27618085 | 0.782409165 | 0.974846667 |
| 0.22256679 | -0.276180702 | 0.782409279 | 0.974846667 |
| 0.313390871 | -0.276096754 | 0.782473754 | 0.974897125 |
| 0.375345873 | 0.276064928 | 0.782498197 | 0.974897705 |
| 0.817100912 | 0.275949773 | 0.782586644 | 0.974967063 |
| 0.140761053 | -0.275930006 | 0.782601827 | 0.974967063 |
| 0.164426154 | -0.275859505 | 0.782655978 | 0.97500465 |
| 0.569031713 | 0.275802219 | 0.782699979 | 0.97502959 |
| 0.405092406 | -0.275645365 | 0.782820463 | 0.975087552 |
| 3.240478859 | 0.27562033 | 0.782839693 | 0.975087552 |
| 0.894374832 | -0.275599802 | 0.782855462 | 0.975087552 |
| 0.264361299 | 0.275589486 | 0.782863386 | 0.975087552 |
| 0.318902953 | 0.275585534 | 0.782866422 | 0.975087552 |
| 1.367996587 | -0.275550853 | 0.782893062 | 0.975089223 |
| 0.631629458 | 0.275499847 | 0.782932243 | 0.975089223 |
| 0.52928256 | -0.275477012 | 0.782949784 | 0.975089223 |
| 2.092287572 | 0.275451716 | 0.782969217 | 0.975089223 |
| 0.137909726 | 0.275427685 | 0.782987677 | 0.975089223 |
| 3.233990803 | 0.27537265 | 0.783029954 | 0.975099321 |
| 0.838061811 | -0.275332849 | 0.78306053 | 0.975099321 |
| 1.687746259 | 0.275304502 | 0.783082306 | 0.975099321 |
| 0.191142682 | 0.275292251 | 0.783091717 | 0.975099321 |
| 0.137596642 | -0.275223769 | 0.783144327 | 0.975134966 |
| 1.34927403 | -0.275191685 | 0.783168975 | 0.975135793 |
| 0.53089345 | 0.27511682 | 0.78322649 | 0.97516807 |
| 0.528195519 | 0.275095502 | 0.783242867 | 0.97516807 |
| 2.661777164 | -0.275031815 | 0.783291796 | 0.975199125 |
| 0.51157685 | -0.274979206 | 0.783332214 | 0.975219584 |
| 0.639450539 | 0.274921797 | 0.78337632 | 0.975244632 |
| 0.202889769 | -0.274884528 | 0.783404954 | 0.975250417 |
| 3.239337631 | -0.274656241 | 0.783580353 | 0.975333848 |
| 0.070621581 | -0.274607663 | 0.783617679 | 0.975333848 |
| 0.149590382 | -0.274564049 | 0.78365119 | 0.975333848 |
| 1.578075063 | -0.274562706 | 0.783652221 | 0.975333848 |

| | | | |
|---|---|---|---|
| 0.318084621 | 0.274555112 | 0.783658057 | 0.975333848 |
| 0.416349179 | -0.274498774 | 0.783701346 | 0.975333848 |
| 0.864022877 | -0.274478837 | 0.783716665 | 0.975333848 |
| 0.130007143 | 0.274478098 | 0.783717233 | 0.975333848 |
| 0.327508143 | 0.274416285 | 0.783764729 | 0.975333848 |
| 0.562482574 | -0.27440633 | 0.783772379 | 0.975333848 |
| 3.231594468 | 0.274404478 | 0.783773802 | 0.975333848 |
| 0.355142271 | -0.274400573 | 0.783776803 | 0.975333848 |
| 2.140869968 | -0.274391432 | 0.783783827 | 0.975333848 |
| 0.41449461 | -0.274337607 | 0.783825186 | 0.975355464 |
| 2.680078167 | 0.274293581 | 0.783859017 | 0.975357164 |
| 3.234296067 | 0.274273391 | 0.783874531 | 0.975357164 |
| 0.150846445 | 0.274196241 | 0.783933817 | 0.975400088 |
| 1.618296151 | -0.27416606 | 0.783957009 | 0.975400088 |
| 1.518808846 | -0.274026088 | 0.784064574 | 0.975484303 |
| 0.444234086 | 0.27399548 | 0.784088096 | 0.975484303 |
| 1.122217324 | 0.273977743 | 0.784101726 | 0.975484303 |
| 1.21431381 | -0.273893996 | 0.784166085 | 0.975484303 |
| 0.309676306 | 0.27387753 | 0.78417874 | 0.975484303 |
| 1.210537183 | -0.273876128 | 0.784179818 | 0.975484303 |
| 1.061271842 | 0.273847048 | 0.784202166 | 0.975484303 |
| 0.132848867 | 0.273827787 | 0.784216969 | 0.975484303 |
| 3.233991992 | 0.273696386 | 0.784317955 | 0.975484303 |
| 2.650042571 | -0.273686592 | 0.784325482 | 0.975484303 |
| 1.199087595 | 0.273659563 | 0.784346256 | 0.975484303 |
| 1.164250588 | -0.273657087 | 0.784348159 | 0.975484303 |
| 3.23711195 | -0.273654445 | 0.78435019 | 0.975484303 |
| 0.644410105 | 0.273588125 | 0.784401161 | 0.975484303 |
| 0.157421439 | 0.273576764 | 0.784409893 | 0.975484303 |
| 2.775831942 | -0.273399831 | 0.784545883 | 0.975484303 |
| 0.731560865 | -0.273395691 | 0.784549065 | 0.975484303 |
| 0.490542038 | -0.2733665 | 0.784571501 | 0.975484303 |
| 1.082004104 | 0.273309651 | 0.784615197 | 0.975484303 |
| 1.5598608 | 0.273296901 | 0.784624997 | 0.975484303 |
| 0.127527418 | -0.273284874 | 0.784634242 | 0.975484303 |
| 3.234593822 | -0.273277969 | 0.784639549 | 0.975484303 |
| 0.262801749 | -0.273256868 | 0.784655769 | 0.975484303 |
| 0.663966505 | 0.2732328 | 0.784674268 | 0.975484303 |
| 1.542643031 | -0.273213621 | 0.78468901 | 0.975484303 |
| 1.051680907 | 0.273161757 | 0.784728876 | 0.975484303 |
| 0.248252422 | 0.273151316 | 0.784736901 | 0.975484303 |
| 0.845390912 | -0.273112334 | 0.784766866 | 0.975484303 |
| 3.230032871 | -0.273066657 | 0.784801977 | 0.975484303 |
| 1.146855812 | -0.273045507 | 0.784818235 | 0.975484303 |
| 0.36608402 | -0.272986706 | 0.784863435 | 0.975484303 |

| | | | |
|---|---|---|---|
| 0.689576618 | -0.272970871 | 0.784875607 | 0.975484303 |
| 1.641957711 | -0.272949747 | 0.784891845 | 0.975484303 |
| 1.038477274 | -0.272943254 | 0.784896836 | 0.975484303 |
| 2.065517448 | 0.272892904 | 0.784935541 | 0.975484303 |
| 1.732572422 | 0.272875114 | 0.784949217 | 0.975484303 |
| 1.377166402 | 0.27286044 | 0.784960497 | 0.975484303 |
| 0.123781827 | 0.272831403 | 0.784982819 | 0.975484303 |
| 0.611865203 | 0.272818213 | 0.784992958 | 0.975484303 |
| 0.410050112 | 0.2728178 | 0.784993276 | 0.975484303 |
| 2.701808333 | 0.272798146 | 0.785008385 | 0.975484303 |
| 0.23489816 | 0.272680958 | 0.785098474 | 0.97554105 |
| 0.318675885 | 0.272632437 | 0.785135775 | 0.97554105 |
| 1.09976454 | 0.272573862 | 0.785180806 | 0.97554105 |
| 0.306204551 | 0.272536558 | 0.785209486 | 0.97554105 |
| 0.546301397 | 0.272475034 | 0.785256786 | 0.97554105 |
| 0.18067409 | -0.272457031 | 0.785270626 | 0.97554105 |
| 0.228040607 | 0.27243969 | 0.785283958 | 0.97554105 |
| 0.374473633 | -0.272425891 | 0.785294567 | 0.97554105 |
| 0.264674429 | -0.272405341 | 0.785310366 | 0.97554105 |
| 0.333272525 | -0.272364772 | 0.785341557 | 0.97554105 |
| 0.10008979 | -0.272363801 | 0.785342304 | 0.97554105 |
| 0.212210209 | -0.272328182 | 0.785369689 | 0.97554105 |
| 2.707725658 | -0.272309108 | 0.785384354 | 0.97554105 |
| 0.275933365 | 0.272275104 | 0.785410497 | 0.97554105 |
| 0.260945484 | 0.272267076 | 0.78541667 | 0.97554105 |
| 3.233495029 | 0.272229216 | 0.785445779 | 0.97554105 |
| 0.158617832 | 0.272184109 | 0.78548046 | 0.97554105 |
| 0.227083451 | 0.272155949 | 0.785502112 | 0.97554105 |
| 0.552718934 | 0.272145775 | 0.785509934 | 0.97554105 |
| 0.358853233 | 0.272000947 | 0.785621291 | 0.975629427 |
| 0.170930564 | 0.271976644 | 0.785639978 | 0.975629427 |
| 0.198486155 | 0.2719596 | 0.785653084 | 0.975629427 |
| 0.133999393 | 0.27190397 | 0.785695859 | 0.975652747 |
| 0.0943302 | 0.271843785 | 0.785742137 | 0.97566716 |
| 0.334478043 | 0.271826458 | 0.78575546 | 0.97566716 |
| 0.49194586 | 0.271734821 | 0.785825925 | 0.975724858 |
| 2.168189738 | -0.271621986 | 0.785912693 | 0.975802793 |
| 1.618285891 | -0.271549408 | 0.785968505 | 0.97584229 |
| 0.338862583 | 0.271447557 | 0.786046829 | 0.975909735 |
| 1.12892257 | 0.271314014 | 0.786149529 | 0.97594282 |
| 0.326205487 | -0.271262166 | 0.786189403 | 0.97594282 |
| 3.233058813 | -0.271255236 | 0.786194733 | 0.97594282 |
| 1.671767231 | -0.271226374 | 0.786216929 | 0.97594282 |
| 0.319622069 | 0.271206848 | 0.786231946 | 0.97594282 |
| 0.525776793 | 0.271187211 | 0.786247049 | 0.97594282 |

| | | | |
|---:|---:|---:|---:|
| 1.508292656 | 0.27116612 | 0.786263269 | 0.97594282 |
| 0.13011338 | -0.271148401 | 0.786276897 | 0.97594282 |
| 1.544401363 | -0.271124299 | 0.786295433 | 0.97594282 |
| 0.275591191 | -0.271100789 | 0.786313515 | 0.97594282 |
| 0.306292596 | -0.27101202 | 0.786381787 | 0.975972453 |
| 3.24183887 | 0.27098127 | 0.786405438 | 0.975972453 |
| 0.816355313 | -0.270976114 | 0.786409403 | 0.975972453 |
| 3.23036011 | -0.270919531 | 0.786452923 | 0.975996671 |
| 3.235439909 | -0.270882384 | 0.786481494 | 0.976002338 |
| 0.410035627 | -0.270798361 | 0.78654612 | 0.97603507 |
| 0.288747558 | -0.27078567 | 0.786555882 | 0.97603507 |
| 0.468507482 | 0.270737474 | 0.786592952 | 0.976051281 |
| 0.383223294 | 0.270700589 | 0.786621324 | 0.976056697 |
| 0.648602713 | -0.270619474 | 0.786683717 | 0.976104326 |
| 0.969703183 | 0.270504013 | 0.78677253 | 0.976159673 |
| 0.426092938 | -0.270479852 | 0.786791115 | 0.976159673 |
| 0.254269694 | 0.270467846 | 0.786800351 | 0.976159673 |
| 3.228990873 | 0.270372536 | 0.786873667 | 0.976220845 |
| 0.149903929 | 0.270305728 | 0.786925059 | 0.976239793 |
| 0.199076257 | -0.270264624 | 0.786956679 | 0.976239793 |
| 2.6683789 | -0.270236898 | 0.786978008 | 0.976239793 |
| 0.118475383 | 0.270208485 | 0.786999866 | 0.976239793 |
| 0.849878164 | -0.270187525 | 0.787015989 | 0.976239793 |
| 0.248503458 | 0.27011002 | 0.787075613 | 0.976239793 |
| 1.711946515 | 0.270095004 | 0.787087165 | 0.976239793 |
| 0.385392885 | 0.270085868 | 0.787094194 | 0.976239793 |
| 0.513217388 | 0.270038466 | 0.787130661 | 0.976239793 |
| 0.512554362 | 0.27003382 | 0.787134235 | 0.976239793 |
| 1.464970979 | 0.269978905 | 0.787176483 | 0.976239793 |
| 1.669561897 | -0.269978139 | 0.787177072 | 0.976239793 |
| 0.285736748 | 0.269852438 | 0.787273779 | 0.976279128 |
| 2.15960029 | -0.269838889 | 0.787284203 | 0.976279128 |
| 1.19047214 | 0.269822881 | 0.787296519 | 0.976279128 |
| 1.133183497 | 0.26981207 | 0.787304836 | 0.976279128 |
| 0.289150626 | -0.269758504 | 0.787346049 | 0.976282 |
| 1.307285542 | -0.26974664 | 0.787355177 | 0.976282 |
| 1.112400332 | 0.269677698 | 0.787408219 | 0.976317995 |
| 0.227159252 | -0.269568573 | 0.78749218 | 0.976373413 |
| 0.463729624 | 0.269520252 | 0.78752936 | 0.976373413 |
| 0.384631876 | 0.269496701 | 0.78754748 | 0.976373413 |
| 3.234161028 | -0.269494764 | 0.787548971 | 0.976373413 |
| 0.615416871 | 0.269322159 | 0.787681782 | 0.976408496 |
| 0.103629959 | 0.26930581 | 0.787694362 | 0.976408496 |
| 0.687369621 | -0.269152449 | 0.787812371 | 0.976408496 |
| 0.14574945 | -0.269088662 | 0.787861455 | 0.976408496 |

| | | | |
|---|---|---|---|
| 2.051811326 | -0.269002562 | 0.787927711 | 0.976408496 |
| 0.12845702 | 0.268992411 | 0.787935523 | 0.976408496 |
| 2.131759176 | 0.268988519 | 0.787938518 | 0.976408496 |
| 0.479173113 | 0.268971708 | 0.787951455 | 0.976408496 |
| 1.591259907 | -0.268963037 | 0.787958127 | 0.976408496 |
| 1.346660784 | -0.268931275 | 0.787982569 | 0.976408496 |
| 1.556421264 | 0.268921297 | 0.787990248 | 0.976408496 |
| 0.162165164 | -0.268866099 | 0.788032726 | 0.976408496 |
| 1.669556909 | 0.268861727 | 0.78803609 | 0.976408496 |
| 0.194081949 | 0.268854386 | 0.78804174 | 0.976408496 |
| 2.69991686 | -0.268792895 | 0.788089061 | 0.976408496 |
| 1.066433844 | 0.268756385 | 0.788117158 | 0.976408496 |
| 0.500730678 | -0.268724071 | 0.788142027 | 0.976408496 |
| 0.64752876 | 0.268693798 | 0.788165325 | 0.976408496 |
| 0.32560577 | -0.268630747 | 0.788213849 | 0.976408496 |
| 1.943286992 | 0.268587921 | 0.788246808 | 0.976408496 |
| 2.672857462 | 0.268558874 | 0.788269164 | 0.976408496 |
| 1.54203891 | -0.268534042 | 0.788288275 | 0.976408496 |
| 0.133327573 | -0.268528104 | 0.788292845 | 0.976408496 |
| 0.255461791 | 0.26850715 | 0.788308972 | 0.976408496 |
| 0.298374005 | -0.268505784 | 0.788310023 | 0.976408496 |
| 0.149118706 | 0.268489626 | 0.788322459 | 0.976408496 |
| 0.468357166 | -0.268481873 | 0.788328426 | 0.976408496 |
| 3.229728449 | -0.268471567 | 0.788336358 | 0.976408496 |
| 0.615693931 | 0.268437805 | 0.788362343 | 0.976408496 |
| 0.455963884 | -0.268293676 | 0.788473274 | 0.976408496 |
| 1.721558333 | -0.26826036 | 0.788498916 | 0.976408496 |
| 0.136020723 | -0.26825377 | 0.788503989 | 0.976408496 |
| 2.688863396 | -0.268248733 | 0.788507865 | 0.976408496 |
| 1.598684866 | -0.268217958 | 0.788531553 | 0.976408496 |
| 1.285326691 | 0.26820862 | 0.78853874 | 0.976408496 |
| 2.699792858 | -0.268113786 | 0.788611735 | 0.976408496 |
| 0.206216792 | 0.268104304 | 0.788619033 | 0.976408496 |
| 0.112718951 | -0.268012748 | 0.788689506 | 0.976408496 |
| 1.1569421 | 0.268004265 | 0.788696036 | 0.976408496 |
| 2.696028523 | 0.26796036 | 0.788729831 | 0.976408496 |
| 1.032365594 | 0.26795422 | 0.788734558 | 0.976408496 |
| 1.650424385 | -0.267835976 | 0.788825577 | 0.976408496 |
| 3.235560619 | -0.267811029 | 0.788844781 | 0.976408496 |
| 0.567281403 | -0.267739297 | 0.788899999 | 0.976408496 |
| 3.23528182 | -0.267717719 | 0.78891661 | 0.976408496 |
| 2.067005163 | -0.267673227 | 0.78895086 | 0.976408496 |
| 3.230086719 | -0.267645447 | 0.788972245 | 0.976408496 |
| 0.341990248 | 0.267599537 | 0.789007588 | 0.976408496 |
| 3.233896363 | 0.267591472 | 0.789013796 | 0.976408496 |

| | | | |
| --- | --- | --- | --- |
| 2.654323724 | -0.267482316 | 0.789097828 | 0.976408496 |
| 3.240155838 | 0.267456713 | 0.789117538 | 0.976408496 |
| 3.227474184 | 0.267411073 | 0.789152675 | 0.976408496 |
| 0.280676847 | 0.2673922 | 0.789167204 | 0.976408496 |
| 0.429686258 | 0.267384237 | 0.789173334 | 0.976408496 |
| 1.62742576 | -0.267354431 | 0.789196281 | 0.976408496 |
| 2.618395092 | -0.267329646 | 0.789215363 | 0.976408496 |
| 0.715935787 | 0.267304938 | 0.789234385 | 0.976408496 |
| 1.148018203 | -0.267300071 | 0.789238132 | 0.976408496 |
| 3.231395944 | -0.267289417 | 0.789246335 | 0.976408496 |
| 1.631903535 | -0.267272507 | 0.789259354 | 0.976408496 |
| 0.123235259 | 0.267240945 | 0.789283653 | 0.976408496 |
| 0.276908078 | 0.267230161 | 0.789291955 | 0.976408496 |
| 0.199903459 | -0.267156368 | 0.789348769 | 0.976408496 |
| 3.234040716 | 0.267141075 | 0.789360543 | 0.976408496 |
| 1.368845295 | -0.26712552 | 0.78937252 | 0.976408496 |
| 0.672361929 | 0.267109859 | 0.789384577 | 0.976408496 |
| 1.631620312 | -0.267055349 | 0.789426546 | 0.976408496 |
| 0.467530015 | -0.267040354 | 0.789438091 | 0.976408496 |
| 0.572252081 | -0.26703394 | 0.789443029 | 0.976408496 |
| 2.693344152 | -0.267032812 | 0.789443898 | 0.976408496 |
| 0.431249628 | -0.266895876 | 0.789549332 | 0.976408496 |
| 0.333535895 | 0.26686247 | 0.789575053 | 0.976408496 |
| 0.189755565 | -0.266826486 | 0.789602761 | 0.976408496 |
| 2.079868749 | 0.266820513 | 0.789607359 | 0.976408496 |
| 0.315198555 | 0.266798138 | 0.789624588 | 0.976408496 |
| 1.596511428 | 0.266785739 | 0.789634135 | 0.976408496 |
| 0.085959352 | 0.266741613 | 0.789668112 | 0.976408496 |
| 1.977245394 | 0.266725147 | 0.789680791 | 0.976408496 |
| 1.092503039 | -0.26672203 | 0.789683191 | 0.976408496 |
| 0.148897309 | 0.266716593 | 0.789687377 | 0.976408496 |
| 2.095079487 | -0.266706733 | 0.78969497 | 0.976408496 |
| 0.6641598 | -0.26663274 | 0.789751945 | 0.976408496 |
| 0.105742553 | 0.266595111 | 0.78978092 | 0.976408496 |
| 0.244903902 | -0.266593116 | 0.789782456 | 0.976408496 |
| 0.066491394 | -0.266570311 | 0.789800017 | 0.976408496 |
| 0.527560059 | 0.266493491 | 0.789859172 | 0.976408496 |
| 0.267869374 | -0.266491244 | 0.789860902 | 0.976408496 |
| 0.271057475 | -0.266374419 | 0.789950865 | 0.976408496 |
| 0.430009874 | -0.266332606 | 0.789983064 | 0.976408496 |
| 1.325345692 | 0.266281916 | 0.7900221 | 0.976408496 |
| 0.433819182 | -0.266257972 | 0.790040539 | 0.976408496 |
| 1.682304836 | 0.266216981 | 0.790072106 | 0.976408496 |
| 2.116668246 | 0.266186452 | 0.790095616 | 0.976408496 |
| 0.479340587 | 0.266174785 | 0.790104601 | 0.976408496 |

| | | | |
|---:|---:|---:|---:|
| 0.299599213 | -0.266158975 | 0.790116777 | 0.976408496 |
| 0.056579387 | 0.266156259 | 0.790118869 | 0.976408496 |
| 3.228601032 | 0.266149596 | 0.790124 | 0.976408496 |
| 0.098834288 | -0.266138048 | 0.790132893 | 0.976408496 |
| 0.451584706 | -0.266134308 | 0.790135774 | 0.976408496 |
| 0.086971208 | -0.266118621 | 0.790147855 | 0.976408496 |
| 3.242859946 | 0.266115384 | 0.790150348 | 0.976408496 |
| 0.51978802 | 0.266064938 | 0.790189197 | 0.976408496 |
| 2.693325299 | 0.26606416 | 0.790189797 | 0.976408496 |
| 2.723105023 | 0.266014701 | 0.790227887 | 0.976408496 |
| 0.380183864 | 0.265978429 | 0.790255822 | 0.976408496 |
| 1.084194014 | -0.265915294 | 0.790304446 | 0.976408496 |
| 0.267693366 | 0.265904493 | 0.790312765 | 0.976408496 |
| 0.0877853 | -0.265886698 | 0.79032647 | 0.976408496 |
| 1.16491386 | -0.265886605 | 0.790326541 | 0.976408496 |
| 0.213060639 | 0.265880611 | 0.790331158 | 0.976408496 |
| 0.179984012 | 0.265840599 | 0.790361974 | 0.976408496 |
| 1.142533306 | -0.265805717 | 0.79038884 | 0.976408496 |
| 0.251719915 | -0.265787955 | 0.79040252 | 0.976408496 |
| 0.819891259 | 0.265753306 | 0.790429206 | 0.976408496 |
| 1.111708891 | 0.265748922 | 0.790432584 | 0.976408496 |
| 0.704863315 | -0.265662274 | 0.790499321 | 0.976408496 |
| 0.587598515 | 0.265633391 | 0.790521567 | 0.976408496 |
| 0.341960497 | 0.265615385 | 0.790535436 | 0.976408496 |
| 0.419935144 | 0.265614022 | 0.790536486 | 0.976408496 |
| 0.341259079 | -0.265596172 | 0.790550234 | 0.976408496 |
| 0.608001048 | 0.265596166 | 0.790550239 | 0.976408496 |
| 3.235799223 | -0.265578624 | 0.79056375 | 0.976408496 |
| 0.510529397 | -0.2655129 | 0.790614374 | 0.976408496 |
| 0.223986512 | -0.26550884 | 0.790617501 | 0.976408496 |
| 2.060358287 | -0.265501517 | 0.790623142 | 0.976408496 |
| 2.721293204 | 0.26549698 | 0.790626636 | 0.976408496 |
| 1.630944808 | 0.265496254 | 0.790627195 | 0.976408496 |
| 1.585335909 | 0.265456052 | 0.790658161 | 0.976414573 |
| 3.228757428 | -0.265427509 | 0.790680147 | 0.976414573 |
| 0.19765615 | 0.265386924 | 0.790711408 | 0.976423521 |
| 0.247959085 | -0.265263944 | 0.790806138 | 0.976458266 |
| 2.081366959 | -0.265246012 | 0.790819951 | 0.976458266 |
| 0.413347002 | 0.265224054 | 0.790836866 | 0.976458266 |
| 1.115877921 | -0.26519772 | 0.790857151 | 0.976458266 |
| 0.344349457 | 0.265194506 | 0.790859627 | 0.976458266 |
| 1.660116773 | 0.26515854 | 0.790887332 | 0.976462821 |
| 0.350803022 | -0.265110804 | 0.790924105 | 0.976478569 |
| 0.887449281 | 0.265020857 | 0.790993395 | 0.976534462 |
| 0.387024521 | 0.264962683 | 0.79103821 | 0.976560136 |

| | | | |
|---|---|---|---|
| 0.304838606 | 0.264857687 | 0.791119095 | 0.976569371 |
| 0.397779903 | -0.264836226 | 0.791135628 | 0.976569371 |
| 0.528479229 | -0.264782213 | 0.79117724 | 0.976569371 |
| 0.50144713 | 0.264772289 | 0.791184886 | 0.976569371 |
| 0.753749155 | 0.264755463 | 0.791197848 | 0.976569371 |
| 0.553658944 | 0.264630144 | 0.791294396 | 0.976569371 |
| 2.046516173 | 0.264613934 | 0.791306885 | 0.976569371 |
| 2.732525116 | 0.264595757 | 0.791320889 | 0.976569371 |
| 0.365614067 | -0.26458559 | 0.791328722 | 0.976569371 |
| 0.323401413 | -0.264534266 | 0.791368264 | 0.976569371 |
| 1.61549187 | -0.264525813 | 0.791374777 | 0.976569371 |
| 0.686431516 | 0.264497827 | 0.791396339 | 0.976569371 |
| 1.069571833 | 0.264469143 | 0.791418439 | 0.976569371 |
| 0.750148304 | -0.264428206 | 0.79144998 | 0.976569371 |
| 2.756671585 | -0.264416459 | 0.79145903 | 0.976569371 |
| 1.658713768 | -0.26440206 | 0.791470124 | 0.976569371 |
| 0.527750175 | -0.264397969 | 0.791473276 | 0.976569371 |
| 0.306690745 | 0.264377774 | 0.791488836 | 0.976569371 |
| 2.07396955 | -0.264360619 | 0.791502054 | 0.976569371 |
| 0.119796516 | -0.264308752 | 0.791542017 | 0.976589043 |
| 0.269941219 | 0.264094599 | 0.791707025 | 0.976712174 |
| 0.273964391 | 0.264093503 | 0.79170787 | 0.976712174 |
| 0.602839941 | -0.264085697 | 0.791713885 | 0.976712174 |
| 2.130171821 | -0.263971912 | 0.791801563 | 0.976790701 |
| 0.157530751 | 0.263805005 | 0.791930178 | 0.976847623 |
| 1.569652928 | -0.263756303 | 0.791967707 | 0.976847623 |
| 0.594773818 | -0.26374388 | 0.791977281 | 0.976847623 |
| 0.258132248 | 0.263737609 | 0.791982114 | 0.976847623 |
| 0.551672886 | -0.263617511 | 0.792074664 | 0.976847623 |
| 1.102077301 | -0.263611364 | 0.792079401 | 0.976847623 |
| 1.395543218 | -0.263559635 | 0.792119266 | 0.976847623 |
| 0.507238273 | -0.263557917 | 0.79212059 | 0.976847623 |
| 2.649508081 | -0.263553365 | 0.792124098 | 0.976847623 |
| 1.128653028 | -0.263480469 | 0.792180275 | 0.976847623 |
| 3.239121783 | -0.263479027 | 0.792181387 | 0.976847623 |
| 2.121609585 | -0.26347234 | 0.79218654 | 0.976847623 |
| 3.240295567 | 0.26344388 | 0.792208474 | 0.976847623 |
| 0.767335986 | 0.263402446 | 0.792240405 | 0.976847623 |
| 0.139324307 | 0.263402244 | 0.792240561 | 0.976847623 |
| 0.103357035 | 0.263395407 | 0.792245831 | 0.976847623 |
| 0.181824454 | 0.263326907 | 0.792298622 | 0.976847623 |
| 2.118379053 | 0.26322959 | 0.792373625 | 0.976847623 |
| 2.672866141 | -0.263217365 | 0.792383047 | 0.976847623 |
| 2.115526893 | 0.263199642 | 0.792396706 | 0.976847623 |
| 0.65787079 | 0.263187017 | 0.792406437 | 0.976847623 |

| | | | |
|---|---|---|---|
| 0.418209869 | -0.263183026 | 0.792409513 | 0.976847623 |
| 3.235449968 | 0.263161898 | 0.792425797 | 0.976847623 |
| 2.685285087 | 0.263135537 | 0.792446114 | 0.976847623 |
| 3.2328617 | 0.263108954 | 0.792466603 | 0.976847623 |
| 0.347309252 | 0.263035444 | 0.792523261 | 0.976847623 |
| 1.175506481 | 0.263001271 | 0.792549599 | 0.976847623 |
| 1.123994333 | 0.262991221 | 0.792557346 | 0.976847623 |
| 2.645507768 | -0.26298619 | 0.792561223 | 0.976847623 |
| 0.218010573 | -0.262939606 | 0.792597129 | 0.976847623 |
| 3.233411467 | 0.262924647 | 0.792608659 | 0.976847623 |
| 0.249660527 | 0.262792151 | 0.792710786 | 0.976847623 |
| 0.144293922 | -0.262762748 | 0.79273345 | 0.976847623 |
| 1.609523737 | -0.262760302 | 0.792735335 | 0.976847623 |
| 0.256486398 | -0.262742759 | 0.792748857 | 0.976847623 |
| 0.121773907 | 0.262727827 | 0.792760367 | 0.976847623 |
| 0.166223968 | -0.262727029 | 0.792760982 | 0.976847623 |
| 0.496213804 | 0.262605565 | 0.79285461 | 0.976847623 |
| 1.223343829 | 0.26260257 | 0.792856919 | 0.976847623 |
| 1.590136584 | -0.262589018 | 0.792867366 | 0.976847623 |
| 0.132690317 | -0.262559439 | 0.792890166 | 0.976847623 |
| 3.234573597 | -0.262549025 | 0.792898194 | 0.976847623 |
| 2.819352188 | -0.262526531 | 0.792915533 | 0.976847623 |
| 0.371994048 | 0.262514356 | 0.792924919 | 0.976847623 |
| 0.393557801 | -0.262389589 | 0.793021098 | 0.976847623 |
| 0.219594291 | 0.262382277 | 0.793026735 | 0.976847623 |
| 0.553826656 | -0.262355005 | 0.793047759 | 0.976847623 |
| 0.165587128 | 0.262348941 | 0.793052433 | 0.976847623 |
| 0.664847852 | 0.262342354 | 0.793057511 | 0.976847623 |
| 0.272959828 | 0.262325569 | 0.793070451 | 0.976847623 |
| 1.096497025 | -0.262292497 | 0.793095946 | 0.976847623 |
| 0.762146948 | -0.262285544 | 0.793101306 | 0.976847623 |
| 0.901751689 | 0.262240089 | 0.793136348 | 0.976847623 |
| 0.121313228 | 0.262202999 | 0.793164941 | 0.976847623 |
| 0.326392544 | 0.262197563 | 0.793169132 | 0.976847623 |
| 0.356490964 | -0.262140444 | 0.793213167 | 0.976872264 |
| 2.679588141 | -0.261993245 | 0.79332665 | 0.97692135 |
| 2.712576023 | 0.261952433 | 0.793358115 | 0.97692135 |
| 0.14812694 | 0.261949334 | 0.793360504 | 0.97692135 |
| 0.148915496 | 0.261945392 | 0.793363543 | 0.97692135 |
| 2.140597818 | 0.261932915 | 0.793373163 | 0.97692135 |
| 3.229130773 | -0.261894368 | 0.793402882 | 0.976922214 |
| 1.110375927 | 0.261778633 | 0.793492113 | 0.976922214 |
| 1.110375927 | 0.261778633 | 0.793492113 | 0.976922214 |
| 1.110375927 | 0.261778633 | 0.793492113 | 0.976922214 |
| 3.232239724 | -0.261759895 | 0.793506561 | 0.976922214 |

| | | | |
|---|---|---|---|
| 1.566924109 | 0.26172494 | 0.793533511 | 0.976922214 |
| 0.348311508 | -0.261713854 | 0.793542059 | 0.976922214 |
| 0.396399147 | -0.261679328 | 0.793568679 | 0.976925405 |
| 2.128911889 | 0.26154289 | 0.793673878 | 0.976998747 |
| 0.222670433 | 0.261535694 | 0.793679427 | 0.976998747 |
| 0.493297524 | 0.261438949 | 0.793754024 | 0.976998747 |
| 0.246937548 | -0.261427723 | 0.793762681 | 0.976998747 |
| 0.683958309 | -0.261420066 | 0.793768584 | 0.976998747 |
| 2.661862305 | -0.261387927 | 0.793793367 | 0.976998747 |
| 0.274491194 | 0.261359265 | 0.793815467 | 0.976998747 |
| 3.229358299 | 0.261352747 | 0.793820493 | 0.976998747 |
| 0.242935941 | 0.261250569 | 0.793899283 | 0.977037005 |
| 0.425585547 | 0.261250107 | 0.79389964 | 0.977037005 |
| 0.726340374 | 0.261160392 | 0.793968821 | 0.97709257 |
| 0.191702082 | -0.261117145 | 0.794002171 | 0.977096338 |
| 3.238138954 | 0.261094092 | 0.794019947 | 0.977096338 |
| 0.270986951 | -0.260928386 | 0.794147734 | 0.977190525 |
| 0.18971705 | -0.260901688 | 0.794168323 | 0.977190525 |
| 0.308510188 | 0.260901343 | 0.794168589 | 0.977190525 |
| 0.290150864 | -0.260813078 | 0.794236659 | 0.977244706 |
| 1.071423052 | -0.260767482 | 0.794271822 | 0.97724908 |
| 0.178993508 | 0.260746136 | 0.794288285 | 0.97724908 |
| 1.194602054 | 0.260605732 | 0.794396569 | 0.977352731 |
| 2.09376285 | 0.260490927 | 0.794485113 | 0.977396416 |
| 0.328994465 | -0.260433132 | 0.794529689 | 0.977396416 |
| 3.238924961 | -0.260425164 | 0.794535834 | 0.977396416 |
| 0.843355824 | -0.260417253 | 0.794541936 | 0.977396416 |
| 1.194380396 | 0.260392156 | 0.794561293 | 0.977396416 |
| 0.081589576 | 0.260372682 | 0.794576313 | 0.977396416 |
| 0.174071501 | -0.260322342 | 0.79461514 | 0.977414606 |
| 2.096545327 | -0.260243821 | 0.794675704 | 0.977436837 |
| 1.573038209 | -0.260203218 | 0.794707022 | 0.977436837 |
| 0.86966419 | -0.260180173 | 0.794724798 | 0.977436837 |
| 1.733055459 | -0.260174237 | 0.794729376 | 0.977436837 |
| 1.593872257 | -0.260141011 | 0.794755004 | 0.97743879 |
| 0.105559431 | 0.260021668 | 0.79484706 | 0.977490264 |
| 0.715709632 | 0.25997733 | 0.79488126 | 0.977490264 |
| 1.069754209 | -0.259955766 | 0.794897895 | 0.977490264 |
| 0.269086216 | -0.259895537 | 0.794944354 | 0.977490264 |
| 0.343035931 | 0.259778556 | 0.795034593 | 0.977490264 |
| 0.211150507 | -0.259762562 | 0.795046931 | 0.977490264 |
| 0.685128939 | 0.259748066 | 0.795058113 | 0.977490264 |
| 3.228567432 | 0.259740048 | 0.795064299 | 0.977490264 |
| 2.691271469 | -0.259678293 | 0.795111938 | 0.977490264 |
| 2.111615233 | -0.259666086 | 0.795121355 | 0.977490264 |

| | | | |
|---|---|---|---|
| 1.651962581 | 0.259635997 | 0.795144567 | 0.977490264 |
| 0.163983709 | 0.259575378 | 0.795191331 | 0.977490264 |
| 0.098969422 | 0.259568899 | 0.795196329 | 0.977490264 |
| 1.632468023 | -0.259540683 | 0.795218096 | 0.977490264 |
| 2.080327266 | 0.259472694 | 0.795270548 | 0.977490264 |
| 2.756293796 | -0.259447422 | 0.795290045 | 0.977490264 |
| 1.600837563 | -0.259396717 | 0.795329162 | 0.977490264 |
| 2.149203933 | 0.259391682 | 0.795333047 | 0.977490264 |
| 1.991382112 | 0.259384709 | 0.795338426 | 0.977490264 |
| 2.691492448 | 0.259337193 | 0.795375085 | 0.977490264 |
| 3.229353902 | -0.259331935 | 0.795379141 | 0.977490264 |
| 2.131402107 | 0.259309827 | 0.795396198 | 0.977490264 |
| 1.241236141 | 0.25926519 | 0.795430636 | 0.977490264 |
| 0.410814262 | -0.259256097 | 0.795437651 | 0.977490264 |
| 1.15212739 | 0.259253427 | 0.795439711 | 0.977490264 |
| 0.163616551 | -0.259247027 | 0.795444648 | 0.977490264 |
| 0.4596254 | -0.259241356 | 0.795449024 | 0.977490264 |
| 1.007500628 | 0.259189506 | 0.795489028 | 0.977490264 |
| 0.362187368 | -0.259173838 | 0.795501116 | 0.977490264 |
| 2.09890055 | 0.259151811 | 0.79551811 | 0.977490264 |
| 1.082534912 | -0.259029009 | 0.795612858 | 0.977536504 |
| 3.229217738 | -0.259004727 | 0.795631593 | 0.977536504 |
| 2.05366311 | 0.258996803 | 0.795637707 | 0.977536504 |
| 0.117413804 | -0.258962611 | 0.795664089 | 0.977536504 |
| 0.634036985 | 0.258926189 | 0.795692191 | 0.977536504 |
| 0.301468018 | 0.258908059 | 0.79570618 | 0.977536504 |
| 2.07027916 | -0.258884908 | 0.795724043 | 0.977536504 |
| 0.40192359 | -0.25878005 | 0.795804952 | 0.977606361 |
| 0.091624583 | 0.258706142 | 0.79586198 | 0.977630871 |
| 0.313546518 | -0.258691869 | 0.795872994 | 0.977630871 |
| 2.091341677 | 0.258639538 | 0.795913374 | 0.977650935 |
| 0.134770441 | -0.258577447 | 0.795961286 | 0.977673908 |
| 0.157952788 | -0.258535088 | 0.795993973 | 0.977673908 |
| 2.112792612 | 0.258521815 | 0.796004215 | 0.977673908 |
| 3.232713569 | -0.258440829 | 0.796066709 | 0.977706855 |
| 0.29463639 | 0.258412768 | 0.796088364 | 0.977706855 |
| 1.653387421 | -0.258361892 | 0.796127624 | 0.977706855 |
| 1.395292493 | -0.258332587 | 0.796150239 | 0.977706855 |
| 2.16882611 | 0.258301105 | 0.796174533 | 0.977706855 |
| 0.279144671 | 0.258300082 | 0.796175323 | 0.977706855 |
| 2.197425221 | -0.258164158 | 0.796280218 | 0.977778284 |
| 0.475902811 | -0.258162385 | 0.796281587 | 0.977778284 |
| 2.683651442 | -0.258104971 | 0.796325895 | 0.977803161 |
| 0.362173947 | 0.25804981 | 0.796368466 | 0.977825901 |
| 0.191717685 | 0.257875676 | 0.796502858 | 0.977961381 |

| | | | |
|---|---|---|---|
| 3.236819076 | 0.257776238 | 0.796579604 | 0.977969612 |
| 0.353239215 | -0.257757117 | 0.796594362 | 0.977969612 |
| 2.103594135 | -0.257749111 | 0.796600541 | 0.977969612 |
| 2.684837468 | 0.25774233 | 0.796605775 | 0.977969612 |
| 0.393749447 | -0.257697745 | 0.796640187 | 0.977982328 |
| 2.71138951 | -0.257646264 | 0.796679921 | 0.977988836 |
| 0.670220156 | 0.257628547 | 0.796693596 | 0.977988836 |
| 0.151261624 | 0.257568662 | 0.796739818 | 0.978016048 |
| 0.283144839 | -0.257459326 | 0.79682421 | 0.978050522 |
| 1.119289461 | 0.257457342 | 0.796825742 | 0.978050522 |
| 0.49782318 | -0.257420204 | 0.796854408 | 0.978050522 |
| 3.231406327 | 0.257316722 | 0.796934285 | 0.978050522 |
| 2.130200912 | 0.257305985 | 0.796942572 | 0.978050522 |
| 1.663843376 | 0.257282642 | 0.796960591 | 0.978050522 |
| 0.729746479 | 0.257236238 | 0.796996411 | 0.978050522 |
| 0.711215335 | 0.257200189 | 0.797024238 | 0.978050522 |
| 1.106055492 | 0.257180939 | 0.797039098 | 0.978050522 |
| 0.406879329 | 0.257112719 | 0.797091759 | 0.978050522 |
| 0.680354512 | -0.257100156 | 0.797101457 | 0.978050522 |
| 0.594690044 | 0.257068819 | 0.797125648 | 0.978050522 |
| 0.322034647 | -0.257000547 | 0.797178351 | 0.978050522 |
| 0.146844779 | 0.256959994 | 0.797209657 | 0.978050522 |
| 2.724182446 | -0.256941891 | 0.797223632 | 0.978050522 |
| 0.194985336 | -0.256888387 | 0.797264936 | 0.978050522 |
| 0.319013791 | -0.256881723 | 0.79727008 | 0.978050522 |
| 0.180233586 | 0.256865963 | 0.797282247 | 0.978050522 |
| 0.158015267 | -0.256833303 | 0.79730746 | 0.978050522 |
| 2.090297831 | 0.256827217 | 0.797312158 | 0.978050522 |
| 2.648253578 | -0.256816239 | 0.797320633 | 0.978050522 |
| 1.683597709 | -0.25678677 | 0.797343384 | 0.978050522 |
| 0.963578121 | 0.256776548 | 0.797351275 | 0.978050522 |
| 0.180586182 | 0.256772928 | 0.79735407 | 0.978050522 |
| 1.597668473 | 0.256753211 | 0.797369292 | 0.978050522 |
| 0.077609318 | -0.256659214 | 0.79744186 | 0.978110026 |
| 0.196387404 | -0.256610177 | 0.797479718 | 0.978114235 |
| 0.248830786 | 0.256592448 | 0.797493405 | 0.978114235 |
| 1.299149162 | -0.256550713 | 0.797525627 | 0.978124248 |
| 0.752564448 | 0.256464762 | 0.797591986 | 0.978176128 |
| 0.866070705 | 0.256365287 | 0.797668789 | 0.978197717 |
| 0.636015795 | -0.256349024 | 0.797681346 | 0.978197717 |
| 0.402042508 | -0.256328851 | 0.797696921 | 0.978197717 |
| 0.387794645 | 0.256317317 | 0.797705827 | 0.978197717 |
| 0.108858873 | -0.25625458 | 0.797754266 | 0.978204642 |
| 1.582379432 | -0.256247682 | 0.797759593 | 0.978204642 |
| 0.320739643 | 0.256194726 | 0.797800481 | 0.978210428 |

| | | | |
|---|---|---|---|
| 0.213877874 | -0.256156036 | 0.797830354 | 0.978210428 |
| 3.232851904 | -0.256122386 | 0.797856337 | 0.978210428 |
| 0.22734121 | 0.25611693 | 0.79786055 | 0.978210428 |
| 1.702560055 | -0.256014604 | 0.797939561 | 0.978221314 |
| 0.40929347 | -0.255985975 | 0.797961667 | 0.978221314 |
| 1.117677561 | 0.255975672 | 0.797969622 | 0.978221314 |
| 0.167350301 | 0.255811741 | 0.798096207 | 0.978221314 |
| 0.166275248 | -0.255781344 | 0.79811968 | 0.978221314 |
| 0.452180563 | -0.255768845 | 0.798129332 | 0.978221314 |
| 0.50217359 | -0.255748744 | 0.798144854 | 0.978221314 |
| 1.209857361 | -0.255740996 | 0.798150837 | 0.978221314 |
| 1.079614631 | 0.255725385 | 0.798162892 | 0.978221314 |
| 1.657513779 | -0.255691366 | 0.798189163 | 0.978221314 |
| 0.697139593 | -0.255667521 | 0.798207576 | 0.978221314 |
| 0.697139593 | -0.255667521 | 0.798207576 | 0.978221314 |
| 1.18741218 | -0.255641626 | 0.798227573 | 0.978221314 |
| 0.111918023 | -0.255630824 | 0.798235915 | 0.978221314 |
| 0.25262736 | -0.255569625 | 0.798283175 | 0.978221314 |
| 0.354951856 | 0.255530617 | 0.798313299 | 0.978221314 |
| 0.19343569 | -0.255496811 | 0.798339406 | 0.978221314 |
| 0.305802242 | 0.255465784 | 0.798363367 | 0.978221314 |
| 0.629236595 | -0.25545821 | 0.798369217 | 0.978221314 |
| 1.233653178 | 0.25544264 | 0.798381241 | 0.978221314 |
| 0.788102077 | -0.255437462 | 0.79838524 | 0.978221314 |
| 0.210254776 | -0.255399201 | 0.798414788 | 0.978221314 |
| 1.653902155 | -0.255388823 | 0.798422802 | 0.978221314 |
| 3.229624308 | -0.255328547 | 0.798469353 | 0.978248868 |
| 2.117810104 | 0.255266679 | 0.798517134 | 0.978277929 |
| 0.190389358 | -0.255190255 | 0.798576158 | 0.978320761 |
| 0.622509038 | -0.255039988 | 0.798692214 | 0.978433458 |
| 1.597626297 | 0.254967252 | 0.798748393 | 0.978472798 |
| 0.806598863 | 0.254831936 | 0.798852908 | 0.978571345 |
| 0.506304123 | -0.254784079 | 0.798889873 | 0.978587143 |
| 0.093312626 | 0.25456892 | 0.799056066 | 0.978700531 |
| 0.42713039 | -0.254566279 | 0.799058107 | 0.978700531 |
| 0.187349843 | -0.254556103 | 0.799065967 | 0.978700531 |
| 0.153097349 | -0.254539586 | 0.799078726 | 0.978700531 |
| 3.238550311 | -0.254463221 | 0.799137715 | 0.978710078 |
| 3.238550311 | -0.254463221 | 0.799137715 | 0.978710078 |
| 3.231141424 | 0.254418691 | 0.799172113 | 0.978710078 |
| 0.146185247 | -0.254349865 | 0.799225279 | 0.978710078 |
| 0.39822982 | 0.25434483 | 0.799229169 | 0.978710078 |
| 0.811555473 | -0.254342523 | 0.799230951 | 0.978710078 |
| 3.233318636 | -0.25427374 | 0.799284085 | 0.978742082 |
| 3.235670395 | 0.254246367 | 0.799305232 | 0.978742082 |

| | | | |
|---|---|---|---|
| 0.112350637 | -0.254088968 | 0.799426826 | 0.978848672 |
| 0.830573854 | 0.254047129 | 0.799459148 | 0.978848672 |
| 0.870070504 | 0.253996644 | 0.799498151 | 0.978848672 |
| 0.372840389 | 0.253996469 | 0.799498286 | 0.978848672 |
| 1.033980002 | -0.253977869 | 0.799512655 | 0.978848672 |
| 3.232988998 | 0.253869621 | 0.799596285 | 0.978921582 |
| 0.242880131 | -0.253779618 | 0.79966582 | 0.978977234 |
| 0.103762295 | 0.253700702 | 0.799726792 | 0.979022399 |
| 1.6930692 | -0.253628099 | 0.799782887 | 0.97906159 |
| 2.098469645 | -0.253562231 | 0.799833779 | 0.979094411 |
| 0.082267131 | -0.253510529 | 0.799873726 | 0.979113833 |
| 0.516443427 | 0.25340388 | 0.79995613 | 0.979156028 |
| 2.094931733 | 0.253373858 | 0.799979327 | 0.979156028 |
| 0.644833634 | -0.253372411 | 0.799980445 | 0.979156028 |
| 2.716255506 | 0.253300945 | 0.800035666 | 0.979194139 |
| 0.225148494 | -0.253236853 | 0.80008519 | 0.979207652 |
| 3.234924038 | -0.253199678 | 0.800113915 | 0.979207652 |
| 2.764025102 | -0.253164589 | 0.800141029 | 0.979207652 |
| 0.157263923 | -0.253161983 | 0.800143043 | 0.979207652 |
| 0.16870478 | 0.253112202 | 0.80018151 | 0.979218162 |
| 0.840879637 | 0.253088534 | 0.800199799 | 0.979218162 |
| 0.531986114 | 0.252999941 | 0.800268259 | 0.979272463 |
| 0.230156027 | 0.252910662 | 0.80033725 | 0.979299772 |
| 0.29696323 | 0.252792189 | 0.800428804 | 0.979299772 |
| 3.232644026 | -0.252741879 | 0.800467684 | 0.979299772 |
| 1.538316957 | 0.252678399 | 0.800516742 | 0.979299772 |
| 1.115154812 | -0.252605233 | 0.800573286 | 0.979299772 |
| 2.125498872 | -0.252547803 | 0.80061767 | 0.979299772 |
| 0.769913417 | -0.252512255 | 0.800645143 | 0.979299772 |
| 0.244761969 | -0.252500518 | 0.800654213 | 0.979299772 |
| 0.179193418 | -0.252490269 | 0.800662135 | 0.979299772 |
| 0.356435211 | -0.252350474 | 0.800770177 | 0.979299772 |
| 2.58511294 | 0.252298906 | 0.800810033 | 0.979299772 |
| 0.617198274 | 0.252294505 | 0.800813435 | 0.979299772 |
| 0.566352699 | -0.252283158 | 0.800822205 | 0.979299772 |
| 2.154534289 | 0.252226117 | 0.800866292 | 0.979299772 |
| 1.147279439 | 0.252198949 | 0.80088729 | 0.979299772 |
| 0.408957275 | -0.252186635 | 0.800896808 | 0.979299772 |
| 0.072976358 | -0.252173603 | 0.800906881 | 0.979299772 |
| 0.221283914 | 0.252151582 | 0.800923901 | 0.979299772 |
| 2.791855579 | 0.252119168 | 0.800948954 | 0.979299772 |
| 3.236023779 | -0.252016673 | 0.801028177 | 0.979299772 |
| 2.085991048 | -0.251918902 | 0.801103749 | 0.979299772 |
| 0.135886133 | 0.251908894 | 0.801111485 | 0.979299772 |
| 0.542557391 | 0.251858193 | 0.801150675 | 0.979299772 |

| | | | |
|---|---|---|---|
| 2.131463019 | -0.251857883 | 0.801150915 | 0.979299772 |
| 3.24006882 | -0.251775822 | 0.801214346 | 0.979299772 |
| 0.354124485 | -0.251746634 | 0.801236909 | 0.979299772 |
| 0.256652676 | -0.251683992 | 0.801285331 | 0.979299772 |
| 1.583796701 | -0.251660587 | 0.801303423 | 0.979299772 |
| 3.241777247 | 0.251649479 | 0.80131201 | 0.979299772 |
| 0.227787204 | 0.251644694 | 0.801315709 | 0.979299772 |
| 0.325326644 | -0.2516368 | 0.801321812 | 0.979299772 |
| 2.241790592 | 0.251526109 | 0.801407379 | 0.979299772 |
| 3.231419254 | 0.251512234 | 0.801418105 | 0.979299772 |
| 0.170732764 | -0.251458003 | 0.801460028 | 0.979299772 |
| 0.386462574 | -0.251447533 | 0.801468121 | 0.979299772 |
| 0.069947549 | -0.251430927 | 0.801480959 | 0.979299772 |
| 0.613986059 | -0.251426752 | 0.801484186 | 0.979299772 |
| 3.232166148 | -0.251421232 | 0.801488454 | 0.979299772 |
| 0.201837067 | -0.251405145 | 0.80150089 | 0.979299772 |
| 0.237998208 | 0.251396908 | 0.801507258 | 0.979299772 |
| 0.1312288 | 0.251383184 | 0.801517867 | 0.979299772 |
| 1.638496948 | -0.251371759 | 0.8015267 | 0.979299772 |
| 0.558185535 | -0.251354973 | 0.801539676 | 0.979299772 |
| 0.403241408 | -0.25134346 | 0.801548577 | 0.979299772 |
| 0.433810143 | -0.251323632 | 0.801563906 | 0.979299772 |
| 3.236815642 | 0.251320969 | 0.801565964 | 0.979299772 |
| 0.182828103 | 0.2512213 | 0.801643018 | 0.979299772 |
| 0.653835518 | 0.251164088 | 0.801687249 | 0.979299772 |
| 1.099245428 | 0.251119259 | 0.801721907 | 0.979299772 |
| 0.454988986 | -0.25110132 | 0.801735775 | 0.979299772 |
| 0.105801415 | 0.251092401 | 0.801742671 | 0.979299772 |
| 0.13459998 | 0.251089398 | 0.801744993 | 0.979299772 |
| 1.083053061 | 0.251073412 | 0.801757352 | 0.979299772 |
| 1.594939197 | -0.251065148 | 0.801763741 | 0.979299772 |
| 0.19915875 | -0.251020905 | 0.801797947 | 0.979299772 |
| 3.233126171 | -0.250983663 | 0.80182674 | 0.979299772 |
| 2.689879972 | 0.250971194 | 0.80183638 | 0.979299772 |
| 0.629335003 | -0.25092836 | 0.801869498 | 0.979299772 |
| 1.691868287 | 0.25092798 | 0.801869791 | 0.979299772 |
| 0.22162927 | 0.250900009 | 0.801891417 | 0.979299772 |
| 1.249453129 | 0.250811527 | 0.801959829 | 0.979299772 |
| 0.335464985 | -0.250801582 | 0.801967518 | 0.979299772 |
| 0.255403697 | 0.250801388 | 0.801967669 | 0.979299772 |
| 1.60136575 | -0.250744027 | 0.802012019 | 0.979299772 |
| 2.729675419 | 0.250717696 | 0.802032378 | 0.979299772 |
| 0.552426101 | -0.250682746 | 0.802059401 | 0.979299772 |
| 2.032830318 | 0.250635495 | 0.802095937 | 0.979299772 |
| 0.730627482 | 0.250532786 | 0.802175353 | 0.979299772 |

| | | | |
|---|---|---|---|
| 0.196628112 | 0.250519981 | 0.802185254 | 0.979299772 |
| 0.51993986 | 0.25050475 | 0.802197032 | 0.979299772 |
| 0.886469494 | -0.250493862 | 0.802205451 | 0.979299772 |
| 0.212446969 | -0.250492306 | 0.802206654 | 0.979299772 |
| 0.348017388 | -0.250491518 | 0.802207263 | 0.979299772 |
| 0.073444276 | -0.250430573 | 0.802254389 | 0.979299772 |
| 2.762314428 | 0.250362824 | 0.802306777 | 0.979299772 |
| 1.096008084 | -0.250352199 | 0.802314993 | 0.979299772 |
| 0.288509865 | -0.250306499 | 0.802350331 | 0.979299772 |
| 0.172320826 | -0.250280299 | 0.802370591 | 0.979299772 |
| 0.583081131 | -0.250272897 | 0.802376315 | 0.979299772 |
| 0.132908081 | -0.250272585 | 0.802376556 | 0.979299772 |
| 3.232448033 | 0.250259821 | 0.802386426 | 0.979299772 |
| 3.228839635 | 0.250237446 | 0.802403728 | 0.979299772 |
| 1.281504726 | 0.250220199 | 0.802417066 | 0.979299772 |
| 3.23132085 | -0.250112101 | 0.802500658 | 0.979299772 |
| 3.234233394 | -0.250056752 | 0.802543461 | 0.979299772 |
| 1.596808449 | -0.25005293 | 0.802546417 | 0.979299772 |
| 0.39150724 | -0.249914575 | 0.802653412 | 0.979299772 |
| 0.784036205 | -0.249873697 | 0.802685025 | 0.979299772 |
| 3.232201932 | -0.249863365 | 0.802693015 | 0.979299772 |
| 2.112201365 | 0.249844519 | 0.80270759 | 0.979299772 |
| 0.550005276 | -0.249839594 | 0.802711399 | 0.979299772 |
| 1.058448729 | 0.249835945 | 0.802714221 | 0.979299772 |
| 0.239030408 | -0.249762586 | 0.802770955 | 0.979299772 |
| 0.69568477 | 0.249738413 | 0.80278965 | 0.979299772 |
| 0.191605479 | -0.24966167 | 0.802849002 | 0.979299772 |
| 1.104019113 | 0.249545847 | 0.802938582 | 0.979299772 |
| 1.104019113 | 0.249545847 | 0.802938582 | 0.979299772 |
| 1.104019113 | 0.249545847 | 0.802938582 | 0.979299772 |
| 1.104019113 | 0.249545847 | 0.802938582 | 0.979299772 |
| 1.104019113 | 0.249545847 | 0.802938582 | 0.979299772 |
| 0.308075661 | 0.249537644 | 0.802944926 | 0.979299772 |
| 0.161048134 | 0.249511159 | 0.80296541 | 0.979299772 |
| 0.614985854 | -0.249506112 | 0.802969314 | 0.979299772 |
| 3.232507053 | 0.249478148 | 0.802990942 | 0.979299772 |
| 2.099050777 | 0.249415838 | 0.803039135 | 0.979299772 |
| 1.17287523 | 0.249392708 | 0.803057025 | 0.979299772 |
| 1.210098212 | -0.249385704 | 0.803062443 | 0.979299772 |
| 3.230426567 | -0.249385347 | 0.803062719 | 0.979299772 |
| 2.104448255 | -0.249371738 | 0.803073245 | 0.979299772 |
| 3.233423931 | -0.249320986 | 0.803112499 | 0.979299772 |
| 2.102516281 | 0.249261009 | 0.80315889 | 0.979299772 |
| 3.228097538 | -0.249250626 | 0.803166921 | 0.979299772 |
| 0.281495398 | -0.24919343 | 0.803211161 | 0.979299772 |

| | | | |
|---|---|---|---|
| 0.329620102 | -0.249188341 | 0.803215098 | 0.979299772 |
| 1.397604105 | 0.249180737 | 0.803220979 | 0.979299772 |
| 0.073763084 | -0.249179885 | 0.803221638 | 0.979299772 |
| 0.305724869 | 0.249155209 | 0.803240725 | 0.979299772 |
| 0.164404274 | -0.249142893 | 0.803250251 | 0.979299772 |
| 3.235061206 | -0.249142223 | 0.80325077 | 0.979299772 |
| 0.195506963 | 0.249011023 | 0.803352254 | 0.979299772 |
| 0.581696839 | 0.248934322 | 0.803411586 | 0.979299772 |
| 0.340189277 | -0.248931921 | 0.803413443 | 0.979299772 |
| 2.125452188 | -0.248909996 | 0.803430403 | 0.979299772 |
| 2.855863358 | -0.248870472 | 0.803460977 | 0.979299772 |
| 3.233989599 | -0.248863429 | 0.803466425 | 0.979299772 |
| 2.08077469 | 0.248857329 | 0.803471144 | 0.979299772 |
| 2.11142235 | -0.2488506 | 0.803476349 | 0.979299772 |
| 1.098492752 | -0.248843063 | 0.803482179 | 0.979299772 |
| 0.746201576 | -0.248786534 | 0.803525908 | 0.979299772 |
| 0.699248221 | -0.248775661 | 0.803534319 | 0.979299772 |
| 0.326706476 | -0.248752512 | 0.803552227 | 0.979299772 |
| 0.273394159 | -0.248723889 | 0.803574369 | 0.979299772 |
| 1.694874624 | 0.24871264 | 0.80358307 | 0.979299772 |
| 0.754331411 | -0.248668794 | 0.80361699 | 0.979299772 |
| 0.455204916 | -0.248653819 | 0.803628574 | 0.979299772 |
| 0.245374415 | -0.248649374 | 0.803632013 | 0.979299772 |
| 0.429755883 | -0.248637565 | 0.803641148 | 0.979299772 |
| 1.665392153 | -0.248633927 | 0.803643962 | 0.979299772 |
| 0.188862683 | 0.248612147 | 0.803660811 | 0.979299772 |
| 0.482070179 | 0.248604516 | 0.803666715 | 0.979299772 |
| 0.261143585 | -0.248554558 | 0.803705363 | 0.979299772 |
| 0.320865452 | 0.248516817 | 0.80373456 | 0.979299772 |
| 0.522070721 | 0.248451177 | 0.803785341 | 0.979299772 |
| 0.397551937 | -0.248419169 | 0.803810103 | 0.979299772 |
| 2.542755384 | 0.248401733 | 0.803823593 | 0.979299772 |
| 1.152671197 | -0.248401396 | 0.803823854 | 0.979299772 |
| 2.722832799 | 0.248391825 | 0.803831258 | 0.979299772 |
| 0.237344176 | 0.248130696 | 0.804033286 | 0.979497666 |
| 1.571622302 | 0.248119593 | 0.804041877 | 0.979497666 |
| 0.519597735 | 0.248065824 | 0.804083478 | 0.979518997 |
| 1.601933526 | -0.247943892 | 0.804177819 | 0.979566093 |
| 2.657487697 | 0.247925126 | 0.804192339 | 0.979566093 |
| 0.26556682 | -0.247901811 | 0.804210379 | 0.979566093 |
| 0.230485323 | 0.247891302 | 0.80421851 | 0.979566093 |
| 1.025567394 | -0.247730337 | 0.804343057 | 0.97966744 |
| 1.583665823 | -0.247721487 | 0.804349906 | 0.97966744 |
| 0.140350603 | -0.247682472 | 0.804380095 | 0.979674861 |
| 1.646630783 | 0.247627005 | 0.804423014 | 0.979697786 |

| | | | |
|---|---|---|---|
| 0.329504647 | 0.247443009 | 0.804565393 | 0.979717285 |
| 1.131737942 | 0.247399448 | 0.804599101 | 0.979717285 |
| 2.733766798 | -0.247382344 | 0.804612337 | 0.979717285 |
| 2.092869465 | 0.247350063 | 0.804637317 | 0.979717285 |
| 0.471120208 | -0.247305435 | 0.804671853 | 0.979717285 |
| 0.402908612 | 0.247252069 | 0.804713151 | 0.979717285 |
| 2.100567235 | -0.247218436 | 0.804739178 | 0.979717285 |
| 0.280530182 | -0.247217423 | 0.804739962 | 0.979717285 |
| 1.023470418 | -0.247179232 | 0.804769517 | 0.979717285 |
| 1.519978967 | -0.247150213 | 0.804791975 | 0.979717285 |
| 2.103597336 | -0.247112204 | 0.804821389 | 0.979717285 |
| 1.587367773 | -0.247104634 | 0.804827247 | 0.979717285 |
| 0.320679582 | -0.247078237 | 0.804847676 | 0.979717285 |
| 0.429950624 | -0.247055985 | 0.804864897 | 0.979717285 |
| 1.010107534 | 0.24704591 | 0.804872694 | 0.979717285 |
| 0.4920878 | 0.247004906 | 0.804904427 | 0.979717285 |
| 2.716179518 | -0.24698245 | 0.804921806 | 0.979717285 |
| 0.192098843 | 0.246954781 | 0.80494322 | 0.979717285 |
| 0.601781953 | -0.246940951 | 0.804953923 | 0.979717285 |
| 1.382312749 | -0.246939705 | 0.804954887 | 0.979717285 |
| 0.297030614 | -0.246934865 | 0.804958633 | 0.979717285 |
| 1.157730913 | -0.246881519 | 0.80499992 | 0.979717285 |
| 0.135277241 | 0.246867931 | 0.805010435 | 0.979717285 |
| 0.108528006 | 0.246859009 | 0.805017341 | 0.979717285 |
| 0.171567779 | -0.246756981 | 0.805096305 | 0.979773548 |
| 0.123341323 | 0.246729049 | 0.805117924 | 0.979773548 |
| 0.302898703 | 0.246646415 | 0.80518188 | 0.979773548 |
| 2.120101876 | 0.246639917 | 0.805186909 | 0.979773548 |
| 0.233917875 | 0.246589917 | 0.805225608 | 0.979773548 |
| 3.242137988 | 0.246577012 | 0.805235597 | 0.979773548 |
| 0.159272422 | -0.246530766 | 0.805271391 | 0.979773548 |
| 1.096534469 | -0.246477651 | 0.805312503 | 0.979773548 |
| 2.685614403 | 0.24640614 | 0.805367853 | 0.979773548 |
| 1.078021116 | -0.246391667 | 0.805379056 | 0.979773548 |
| 1.078021116 | -0.246391667 | 0.805379056 | 0.979773548 |
| 1.078021116 | -0.246391667 | 0.805379056 | 0.979773548 |
| 0.476497182 | 0.246321472 | 0.80543339 | 0.979773548 |
| 0.318790849 | 0.246295387 | 0.80545358 | 0.979773548 |
| 2.673404312 | 0.246291361 | 0.805456697 | 0.979773548 |
| 1.689936008 | 0.24624759 | 0.805490578 | 0.979773548 |
| 0.154007269 | 0.246244189 | 0.805493211 | 0.979773548 |
| 0.40745969 | -0.246228943 | 0.805505011 | 0.979773548 |
| 0.541701094 | 0.24620773 | 0.805521432 | 0.979773548 |
| 0.115418567 | -0.24608353 | 0.805617572 | 0.979775813 |
| 0.187135497 | -0.246075314 | 0.805623932 | 0.979775813 |

| | | | |
|---|---|---|---|
| 0.783901436 | 0.245991572 | 0.805688756 | 0.979775813 |
| 3.227873562 | -0.245910507 | 0.80575151 | 0.979775813 |
| 3.227913382 | -0.245904536 | 0.805756132 | 0.979775813 |
| 2.763044704 | -0.245850541 | 0.805797931 | 0.979775813 |
| 2.674110375 | 0.245838733 | 0.805807073 | 0.979775813 |
| 0.253489044 | -0.245795846 | 0.805840273 | 0.979775813 |
| 0.685594321 | 0.245762749 | 0.805865895 | 0.979775813 |
| 0.364780333 | -0.245746527 | 0.805878453 | 0.979775813 |
| 0.706751449 | 0.245730632 | 0.805890758 | 0.979775813 |
| 0.662908821 | -0.245672917 | 0.805935439 | 0.979775813 |
| 3.233259793 | 0.245609489 | 0.805984543 | 0.979775813 |
| 0.560796224 | 0.245603543 | 0.805989146 | 0.979775813 |
| 0.411355727 | 0.245601324 | 0.805990864 | 0.979775813 |
| 0.567313433 | -0.245597962 | 0.805993467 | 0.979775813 |
| 1.184424706 | 0.245575604 | 0.806010776 | 0.979775813 |
| 0.531826203 | -0.245565509 | 0.806018592 | 0.979775813 |
| 1.184730954 | 0.245499239 | 0.806069897 | 0.979775813 |
| 0.520985557 | -0.245475325 | 0.806088411 | 0.979775813 |
| 1.626262566 | -0.245436134 | 0.806118754 | 0.979775813 |
| 0.561614438 | -0.245414054 | 0.806135848 | 0.979775813 |
| 0.535340188 | 0.24531752 | 0.806210587 | 0.979775813 |
| 2.094958713 | 0.245315271 | 0.806212328 | 0.979775813 |
| 0.434960598 | -0.245287653 | 0.806233711 | 0.979775813 |
| 0.302187909 | -0.245278705 | 0.806240639 | 0.979775813 |
| 0.166400753 | -0.245243858 | 0.806267619 | 0.979775813 |
| 0.265761943 | -0.245181879 | 0.806315607 | 0.979775813 |
| 0.237208412 | 0.245168982 | 0.806325592 | 0.979775813 |
| 0.867290327 | -0.245142925 | 0.806345767 | 0.979775813 |
| 2.110203999 | 0.245122778 | 0.806361366 | 0.979775813 |
| 0.29217978 | -0.245094797 | 0.806383031 | 0.979775813 |
| 3.231960177 | 0.245083981 | 0.806391406 | 0.979775813 |
| 3.231855169 | -0.245064981 | 0.806406118 | 0.979775813 |
| 0.423041973 | -0.245000125 | 0.806456334 | 0.979775813 |
| 1.516523469 | 0.244969638 | 0.80647994 | 0.979775813 |
| 1.516523469 | 0.244969638 | 0.80647994 | 0.979775813 |
| 1.207613567 | -0.244962159 | 0.806485731 | 0.979775813 |
| 0.455668317 | 0.244945888 | 0.80649833 | 0.979775813 |
| 0.460308709 | 0.244919195 | 0.806518999 | 0.979775813 |
| 1.074186979 | -0.244867322 | 0.806559165 | 0.979775813 |
| 1.143344177 | -0.244843073 | 0.806577941 | 0.979775813 |
| 0.444909213 | 0.244832819 | 0.806585881 | 0.979775813 |
| 3.231817896 | 0.244803241 | 0.806608784 | 0.979775813 |
| 2.092474167 | 0.244788434 | 0.80662025 | 0.979775813 |
| 0.266271637 | 0.244773516 | 0.806631802 | 0.979775813 |
| 2.749371959 | 0.244730266 | 0.806665292 | 0.979777765 |

| | | | |
|---|---|---|---|
| 0.304631077 | -0.244688495 | 0.806697637 | 0.979777765 |
| 3.235568641 | -0.244664048 | 0.806716567 | 0.979777765 |
| 1.639474926 | -0.24461654 | 0.806753356 | 0.979777765 |
| 1.950486993 | 0.244615839 | 0.806753899 | 0.979777765 |
| 3.227880991 | 0.244479272 | 0.806859654 | 0.979860736 |
| 2.793745137 | 0.244465372 | 0.806870417 | 0.979860736 |
| 0.632796118 | -0.244403494 | 0.806918336 | 0.97988966 |
| 0.636902209 | -0.244344268 | 0.806964202 | 0.97991609 |
| 1.679543573 | 0.24431313 | 0.806988316 | 0.979916105 |
| 1.180636788 | -0.244167287 | 0.807101261 | 0.979949897 |
| 2.123276196 | -0.244164829 | 0.807103165 | 0.979949897 |
| 3.230186043 | -0.244120699 | 0.807137342 | 0.979949897 |
| 2.125440083 | 0.244109418 | 0.807146079 | 0.979949897 |
| 1.173827327 | 0.244108181 | 0.807147037 | 0.979949897 |
| 0.102369537 | -0.244059852 | 0.807184466 | 0.979949897 |
| 0.452049779 | -0.244017798 | 0.807217036 | 0.979949897 |
| 0.125654145 | -0.243946988 | 0.807271877 | 0.979949897 |
| 0.521017297 | -0.243931582 | 0.807283809 | 0.979949897 |
| 2.700466751 | -0.243927129 | 0.807287258 | 0.979949897 |
| 0.217352762 | -0.243925274 | 0.807288694 | 0.979949897 |
| 0.09957182 | -0.243893405 | 0.807313377 | 0.979949897 |
| 2.157249587 | -0.243861343 | 0.807338209 | 0.979949897 |
| 0.470810002 | 0.243811696 | 0.807376662 | 0.979949897 |
| 0.454639184 | 0.243802418 | 0.807383847 | 0.979949897 |
| 0.672889825 | 0.24377682 | 0.807403674 | 0.979949897 |
| 0.200010335 | 0.243744573 | 0.80742865 | 0.979949897 |
| 1.595435156 | -0.243693324 | 0.807468344 | 0.979949897 |
| 0.194648203 | 0.243661167 | 0.807493251 | 0.979949897 |
| 2.057162807 | 0.243606535 | 0.807535566 | 0.979949897 |
| 3.233301708 | -0.243579069 | 0.807556841 | 0.979949897 |
| 0.261010701 | 0.243572085 | 0.80756225 | 0.979949897 |
| 0.127462286 | 0.243561438 | 0.807570497 | 0.979949897 |
| 0.47973894 | 0.243497773 | 0.80761981 | 0.979963674 |
| 0.170365627 | -0.243467392 | 0.807643342 | 0.979963674 |
| 3.234115111 | -0.243424142 | 0.807676843 | 0.979963674 |
| 0.55657312 | 0.243357899 | 0.807728155 | 0.979963674 |
| 1.302418224 | -0.243355527 | 0.807729992 | 0.979963674 |
| 0.241915139 | -0.243331509 | 0.807748597 | 0.979963674 |
| 0.27432708 | 0.243258816 | 0.807804906 | 0.979963674 |
| 0.127064296 | 0.243166967 | 0.807876055 | 0.979963674 |
| 0.1150844 | -0.243166638 | 0.80787631 | 0.979963674 |
| 1.220130363 | -0.243162676 | 0.80787938 | 0.979963674 |
| 2.701836728 | 0.243115927 | 0.807915593 | 0.979963674 |
| 2.739440966 | -0.243099624 | 0.807928222 | 0.979963674 |
| 1.220578888 | 0.243089267 | 0.807936246 | 0.979963674 |

| | | | |
|---|---|---|---|
| 0.803131664 | -0.243055707 | 0.807962243 | 0.979963674 |
| 0.274434637 | 0.243047451 | 0.807968639 | 0.979963674 |
| 0.274380354 | -0.243030457 | 0.807981803 | 0.979963674 |
| 2.740226712 | -0.242972577 | 0.808026641 | 0.979963674 |
| 3.230933638 | 0.242885007 | 0.808094481 | 0.979963674 |
| 0.25642616 | 0.242873239 | 0.808103597 | 0.979963674 |
| 0.701028569 | 0.242858105 | 0.808115321 | 0.979963674 |
| 0.701028569 | 0.242858105 | 0.808115321 | 0.979963674 |
| 0.767215719 | 0.242846439 | 0.808124359 | 0.979963674 |
| 3.235461572 | -0.242820451 | 0.808144492 | 0.979963674 |
| 1.214382852 | 0.242769696 | 0.808183812 | 0.979963674 |
| 2.636755447 | 0.24275143 | 0.808197963 | 0.979963674 |
| 2.736336527 | -0.242737807 | 0.808208518 | 0.979963674 |
| 0.200131649 | -0.242680162 | 0.808253176 | 0.979988598 |
| 0.266703529 | -0.242638591 | 0.808285383 | 0.979990375 |
| 0.806805798 | 0.242616047 | 0.808302849 | 0.979990375 |
| 1.0797701 | 0.242544282 | 0.808358449 | 0.979992837 |
| 0.201671207 | -0.242499077 | 0.808393472 | 0.979992837 |
| 1.235612495 | -0.242495107 | 0.808396548 | 0.979992837 |
| 0.290864606 | 0.242488983 | 0.808401293 | 0.979992837 |
| 2.135305115 | -0.242456503 | 0.808426457 | 0.979994124 |
| 2.693704758 | -0.242368321 | 0.808494779 | 0.980037607 |
| 0.421292346 | 0.242318134 | 0.808533663 | 0.980037607 |
| 0.345480968 | 0.242316872 | 0.808534642 | 0.980037607 |
| 2.664658125 | 0.242260904 | 0.808578006 | 0.980051169 |
| 0.749209171 | 0.24224021 | 0.808594039 | 0.980051169 |
| 0.508851891 | 0.24216288 | 0.808653957 | 0.980079978 |
| 0.57206117 | 0.242138043 | 0.808673201 | 0.980079978 |
| 0.798248169 | 0.242098343 | 0.808703962 | 0.980079978 |
| 1.117770432 | -0.242085091 | 0.80871423 | 0.980079978 |
| 1.700466245 | -0.241970886 | 0.808802723 | 0.980085149 |
| 0.12744182 | 0.241945655 | 0.808822273 | 0.980085149 |
| 1.01859019 | -0.241882967 | 0.808870849 | 0.980085149 |
| 0.219433851 | 0.241881444 | 0.808872028 | 0.980085149 |
| 3.233797637 | 0.241875087 | 0.808876955 | 0.980085149 |
| 1.511052263 | 0.241869511 | 0.808881276 | 0.980085149 |
| 0.537503663 | -0.241860394 | 0.80888834 | 0.980085149 |
| 3.240676324 | -0.24183071 | 0.808911342 | 0.980085149 |
| 0.289597717 | 0.241640113 | 0.809059038 | 0.980220066 |
| 2.089191944 | -0.241608818 | 0.809083289 | 0.980220066 |
| 1.223919449 | -0.241593677 | 0.809095022 | 0.980220066 |
| 1.733616116 | -0.241536989 | 0.809138952 | 0.980244078 |
| 1.578343206 | 0.241496937 | 0.80916999 | 0.980252472 |
| 0.604186691 | 0.241446604 | 0.809208996 | 0.980270517 |
| 0.196495896 | 0.241362365 | 0.809274279 | 0.980308256 |

| | | | |
|---|---|---|---|
| 0.938477829 | -0.24134418 | 0.809288372 | 0.980308256 |
| 3.240445664 | 0.241210521 | 0.809391957 | 0.980397508 |
| 0.133970578 | 0.241174674 | 0.809419739 | 0.980397508 |
| 0.080120859 | 0.24110156 | 0.809476403 | 0.980397508 |
| 0.395875416 | -0.241081292 | 0.809492112 | 0.980397508 |
| 0.467161118 | 0.241071159 | 0.809499965 | 0.980397508 |
| 0.423179955 | -0.241017907 | 0.809541238 | 0.980397508 |
| 0.720498106 | 0.240989542 | 0.809563222 | 0.980397508 |
| 0.324590458 | 0.24095826 | 0.809587467 | 0.980397508 |
| 2.727128291 | -0.240935986 | 0.809604731 | 0.980397508 |
| 2.722038465 | 0.240898867 | 0.809633501 | 0.980397508 |
| 0.447290481 | -0.240868547 | 0.809657 | 0.980397508 |
| 2.09803092 | -0.240855895 | 0.809666807 | 0.980397508 |
| 0.179105978 | 0.240800013 | 0.809710119 | 0.980397508 |
| 0.70965041 | -0.240748919 | 0.809749722 | 0.980397508 |
| 3.238918685 | -0.240742163 | 0.809754959 | 0.980397508 |
| 0.28134618 | 0.240733246 | 0.80976187 | 0.980397508 |
| 1.25034559 | 0.240716229 | 0.80977506 | 0.980397508 |
| 0.628576098 | -0.240624271 | 0.809846337 | 0.980397508 |
| 0.86460971 | 0.240615089 | 0.809853454 | 0.980397508 |
| 1.165657611 | -0.240587915 | 0.809874518 | 0.980397508 |
| 0.567100519 | 0.240487234 | 0.809952558 | 0.980397508 |
| 0.094620057 | 0.240478721 | 0.809959158 | 0.980397508 |
| 3.233486484 | -0.240477169 | 0.80996036 | 0.980397508 |
| 3.228092381 | 0.240466818 | 0.809968384 | 0.980397508 |
| 0.173628107 | 0.240451457 | 0.809980291 | 0.980397508 |
| 0.190598276 | -0.240440225 | 0.809988998 | 0.980397508 |
| 1.71318428 | -0.240331985 | 0.810072901 | 0.980410069 |
| 2.159918228 | -0.240325926 | 0.810077598 | 0.980410069 |
| 0.386443535 | -0.240306625 | 0.810092559 | 0.980410069 |
| 0.529970101 | -0.240277295 | 0.810115296 | 0.980410069 |
| 1.570803605 | 0.240269988 | 0.81012096 | 0.980410069 |
| 0.640782972 | -0.240213315 | 0.810164892 | 0.980410069 |
| 2.718397037 | -0.240191032 | 0.810182166 | 0.980410069 |
| 0.331419085 | -0.240149399 | 0.81021444 | 0.980410069 |
| 0.454474005 | -0.240113964 | 0.810241909 | 0.980410069 |
| 1.71439388 | -0.240092594 | 0.810258475 | 0.980410069 |
| 3.231745447 | 0.240068991 | 0.810276773 | 0.980410069 |
| 0.335392622 | 0.240051411 | 0.810290402 | 0.980410069 |
| 0.080352363 | -0.24002245 | 0.810312853 | 0.980410069 |
| 0.238635922 | -0.239923671 | 0.81038943 | 0.980449739 |
| 0.332111339 | 0.239910422 | 0.810399701 | 0.980449739 |
| 3.23735116 | 0.239865872 | 0.810434238 | 0.980449739 |
| 1.654485806 | -0.239845949 | 0.810449684 | 0.980449739 |
| 0.130641331 | 0.239792409 | 0.810491192 | 0.980449739 |

| | | | |
|---|---|---|---|
| 1.692442462 | -0.239765733 | 0.810511873 | 0.980449739 |
| 0.476029827 | 0.239729044 | 0.810540317 | 0.980449739 |
| 0.141668877 | -0.239722375 | 0.810545488 | 0.980449739 |
| 1.068884124 | -0.239634753 | 0.810613421 | 0.980449739 |
| 0.2996443 | -0.239616081 | 0.810627897 | 0.980449739 |
| 0.731173771 | 0.239585648 | 0.810651492 | 0.980449739 |
| 0.965055991 | -0.239564777 | 0.810667674 | 0.980449739 |
| 1.043656644 | 0.239548913 | 0.810679973 | 0.980449739 |
| 1.579692203 | 0.239544694 | 0.810683244 | 0.980449739 |
| 0.351692614 | -0.239336927 | 0.810844334 | 0.980615394 |
| 3.231520942 | 0.239292288 | 0.810878945 | 0.980628083 |
| 0.359799101 | -0.239226215 | 0.810930176 | 0.980659184 |
| 2.20750168 | 0.239129313 | 0.811005313 | 0.980659184 |
| 1.439589963 | -0.239090134 | 0.811035692 | 0.980659184 |
| 0.432681562 | -0.239057376 | 0.811061092 | 0.980659184 |
| 0.169830762 | 0.239050814 | 0.811066181 | 0.980659184 |
| 0.534619513 | 0.239002824 | 0.811103393 | 0.980659184 |
| 1.239127852 | -0.239002133 | 0.811103928 | 0.980659184 |
| 0.492816215 | -0.238988632 | 0.811114398 | 0.980659184 |
| 0.285782473 | -0.238971194 | 0.811127919 | 0.980659184 |
| 3.238885497 | -0.23894282 | 0.811149921 | 0.980659184 |
| 1.18301778 | 0.238916954 | 0.811169979 | 0.980659184 |
| 2.113535974 | -0.238865897 | 0.81120957 | 0.980667262 |
| 0.723997833 | -0.23882302 | 0.811242819 | 0.980667262 |
| 0.207338568 | -0.238815023 | 0.811249021 | 0.980667262 |
| 0.625117945 | -0.238730985 | 0.811314189 | 0.980703416 |
| 0.221846958 | 0.238652018 | 0.811375426 | 0.980703416 |
| 0.396717799 | 0.238568144 | 0.811440469 | 0.980703416 |
| 0.412127648 | -0.238560317 | 0.811446539 | 0.980703416 |
| 1.598401542 | 0.238555491 | 0.811450281 | 0.980703416 |
| 0.301961854 | -0.238526428 | 0.81147282 | 0.980703416 |
| 3.230189186 | 0.238471439 | 0.811515465 | 0.980703416 |
| 2.696187492 | 0.238466071 | 0.811519627 | 0.980703416 |
| 0.469070458 | 0.238452993 | 0.81152977 | 0.980703416 |
| 0.512383 | 0.238402247 | 0.811569125 | 0.980703416 |
| 0.581785767 | -0.238397702 | 0.811572649 | 0.980703416 |
| 3.242474661 | 0.238322719 | 0.811630802 | 0.980703416 |
| 0.549639331 | -0.238308474 | 0.811641849 | 0.980703416 |
| 3.234869443 | 0.238294541 | 0.811652655 | 0.980703416 |
| 0.271553559 | -0.238237596 | 0.811696819 | 0.980703416 |
| 0.290925659 | 0.238236943 | 0.811697325 | 0.980703416 |
| 2.13837458 | -0.238203851 | 0.81172299 | 0.980703416 |
| 1.181058498 | 0.238203212 | 0.811723486 | 0.980703416 |
| 3.238358247 | 0.238092401 | 0.811809429 | 0.980703416 |
| 1.629704152 | 0.238041824 | 0.811848656 | 0.980703416 |

| | | | |
|---|---|---|---|
| 1.140944689 | 0.238032677 | 0.81185575 | 0.980703416 |
| 1.140944689 | 0.238032677 | 0.81185575 | 0.980703416 |
| 1.140944689 | 0.238032677 | 0.81185575 | 0.980703416 |
| 0.227757012 | -0.237990985 | 0.811888086 | 0.980703416 |
| 0.542590213 | -0.237974171 | 0.811901128 | 0.980703416 |
| 0.491579221 | 0.237907395 | 0.81195292 | 0.980703416 |
| 2.0653619 | 0.237889745 | 0.811966609 | 0.980703416 |
| 0.105037885 | 0.237888616 | 0.811967485 | 0.980703416 |
| 0.844159527 | 0.237857834 | 0.811991361 | 0.980703416 |
| 0.18947041 | -0.237709371 | 0.812106515 | 0.980703416 |
| 3.232812844 | -0.237700126 | 0.812113686 | 0.980703416 |
| 2.675662567 | 0.237628457 | 0.812169277 | 0.980703416 |
| 0.697137323 | -0.237583017 | 0.812204524 | 0.980703416 |
| 0.07806599 | -0.237574046 | 0.812211482 | 0.980703416 |
| 0.797984946 | -0.237553474 | 0.81222744 | 0.980703416 |
| 1.113349579 | 0.237542138 | 0.812236233 | 0.980703416 |
| 1.226320498 | 0.237443831 | 0.812312489 | 0.980703416 |
| 0.291556114 | 0.237443239 | 0.812312949 | 0.980703416 |
| 0.085852967 | -0.237419919 | 0.812331039 | 0.980703416 |
| 0.163137737 | -0.237376571 | 0.812364664 | 0.980703416 |
| 0.18100271 | -0.237363577 | 0.812374744 | 0.980703416 |
| 3.237766838 | 0.237360187 | 0.812377373 | 0.980703416 |
| 0.185538392 | 0.237356178 | 0.812380483 | 0.980703416 |
| 1.079411525 | 0.237311329 | 0.812415274 | 0.980703416 |
| 1.566175003 | 0.2372481 | 0.812464323 | 0.980703416 |
| 0.100122884 | -0.237242814 | 0.812468423 | 0.980703416 |
| 1.593746389 | -0.237201314 | 0.812500617 | 0.980703416 |
| 0.823962716 | 0.237178961 | 0.812517958 | 0.980703416 |
| 0.369529131 | -0.237117148 | 0.812565909 | 0.980703416 |
| 0.552717096 | 0.23709494 | 0.812583138 | 0.980703416 |
| 0.129424369 | -0.237064502 | 0.812606751 | 0.980703416 |
| 0.247060499 | -0.237046118 | 0.812621013 | 0.980703416 |
| 0.146407557 | 0.23692992 | 0.812711158 | 0.980703416 |
| 0.273785721 | -0.236928612 | 0.812712173 | 0.980703416 |
| 2.124490653 | 0.236921767 | 0.812717483 | 0.980703416 |
| 2.04848045 | -0.236870678 | 0.812757118 | 0.980703416 |
| 0.2123117 | -0.236869809 | 0.812757793 | 0.980703416 |
| 1.141737487 | -0.236824633 | 0.812792841 | 0.980703416 |
| 0.521083469 | -0.236812464 | 0.812802281 | 0.980703416 |
| 0.684465299 | -0.236776971 | 0.812829818 | 0.980703416 |
| 0.205378955 | -0.236762585 | 0.812840979 | 0.980703416 |
| 0.919934183 | -0.236761622 | 0.812841727 | 0.980703416 |
| 1.115058727 | -0.236750196 | 0.812850591 | 0.980703416 |
| 1.194207452 | 0.236733278 | 0.812863717 | 0.980703416 |
| 0.463743866 | -0.236718482 | 0.812875196 | 0.980703416 |

| | | | |
|---|---|---|---|
| 0.399730495 | -0.236684026 | 0.812901928 | 0.980703416 |
| 1.627616194 | -0.236617365 | 0.812953648 | 0.980703416 |
| 1.114550201 | -0.236610675 | 0.812958838 | 0.980703416 |
| 1.176343067 | -0.236583588 | 0.812979854 | 0.980703416 |
| 2.139228879 | 0.236557144 | 0.81300037 | 0.980703416 |
| 3.240499043 | 0.236540814 | 0.813013041 | 0.980703416 |
| 0.67671411 | -0.236475657 | 0.813063594 | 0.980703416 |
| 0.143165385 | 0.236460306 | 0.813075505 | 0.980703416 |
| 0.661760385 | -0.236455265 | 0.813079417 | 0.980703416 |
| 0.59651602 | -0.236428269 | 0.813100362 | 0.980703416 |
| 3.233507942 | -0.236412691 | 0.813112449 | 0.980703416 |
| 1.641777266 | -0.236345509 | 0.813164576 | 0.980703416 |
| 0.161392659 | -0.236329855 | 0.813176722 | 0.980703416 |
| 2.061377406 | -0.236315388 | 0.813187947 | 0.980703416 |
| 3.239676088 | -0.236288779 | 0.813208593 | 0.980703416 |
| 0.343099881 | -0.236248923 | 0.813239519 | 0.980710929 |
| 0.734218129 | -0.236218578 | 0.813263064 | 0.980710929 |
| 0.54669366 | -0.236177157 | 0.813295204 | 0.980717228 |
| 2.621913773 | 0.236101877 | 0.813353618 | 0.980717228 |
| 0.305568487 | -0.236009876 | 0.813425007 | 0.980717228 |
| 1.688535067 | -0.235987022 | 0.813442741 | 0.980717228 |
| 2.175510798 | 0.235971385 | 0.813454875 | 0.980717228 |
| 2.885115067 | 0.235957594 | 0.813465576 | 0.980717228 |
| 0.475986344 | 0.23594523 | 0.81347517 | 0.980717228 |
| 0.085186137 | -0.235934663 | 0.81348337 | 0.980717228 |
| 2.183971227 | 0.235932075 | 0.813485378 | 0.980717228 |
| 3.231357418 | 0.235884548 | 0.813522259 | 0.98073261 |
| 0.059136544 | -0.235826246 | 0.813567501 | 0.980758071 |
| 2.663844318 | -0.235773125 | 0.813608723 | 0.980778684 |
| 1.195065939 | 0.235717771 | 0.813651679 | 0.980801387 |
| 0.367991018 | -0.2356635 | 0.813693795 | 0.980823075 |
| 1.373634609 | -0.235603599 | 0.81374028 | 0.980850029 |
| 1.176609414 | 0.235556131 | 0.813777118 | 0.980865352 |
| 0.844461963 | -0.235506373 | 0.813815733 | 0.980882818 |
| 0.101421571 | -0.235426178 | 0.81387797 | 0.980895047 |
| 0.231233238 | 0.235423061 | 0.813880389 | 0.980895047 |
| 1.590154218 | 0.235400038 | 0.813898256 | 0.980895047 |
| 0.421963485 | 0.235330539 | 0.813952194 | 0.980930975 |
| 3.230716081 | 0.235265333 | 0.8140028 | 0.980962886 |
| 0.360788585 | -0.235195054 | 0.814057345 | 0.980999541 |
| 3.228132846 | -0.235148675 | 0.81409334 | 0.981003939 |
| 0.119022613 | 0.235105557 | 0.814126806 | 0.981003939 |
| 0.648976845 | 0.235097088 | 0.814133379 | 0.981003939 |
| 0.378963867 | 0.235054267 | 0.814166614 | 0.981014912 |
| 0.494924046 | 0.234978679 | 0.814225281 | 0.981038907 |

| | | | |
|---|---|---|---|
| 0.656641107 | -0.234966434 | 0.814234786 | 0.981038907 |
| 2.108092503 | -0.234930307 | 0.814262826 | 0.98104362 |
| 0.228517806 | 0.234682114 | 0.814455471 | 0.981246646 |
| 0.3727434 | -0.234559857 | 0.814550369 | 0.98131485 |
| 3.230388993 | 0.234530569 | 0.814573105 | 0.98131485 |
| 2.086959951 | -0.234470377 | 0.814619828 | 0.98131485 |
| 0.193120288 | 0.234454102 | 0.814632462 | 0.98131485 |
| 0.368064253 | 0.234439247 | 0.814643993 | 0.98131485 |
| 0.907203408 | 0.234401127 | 0.814673584 | 0.98131485 |
| 0.423212836 | -0.234282178 | 0.814765921 | 0.98131485 |
| 2.060982999 | -0.234280592 | 0.814767152 | 0.98131485 |
| 3.24100902 | 0.234260728 | 0.814782572 | 0.98131485 |
| 2.086621475 | -0.234234412 | 0.814803001 | 0.98131485 |
| 0.762633088 | -0.234204076 | 0.814826551 | 0.98131485 |
| 0.114341912 | -0.234176386 | 0.814848047 | 0.98131485 |
| 1.391482088 | 0.234110545 | 0.81489916 | 0.98131485 |
| 0.432441044 | -0.234082437 | 0.814920981 | 0.98131485 |
| 0.587250253 | 0.234057917 | 0.814940016 | 0.98131485 |
| 2.074830868 | 0.234022782 | 0.814967292 | 0.98131485 |
| 0.205745541 | -0.233997588 | 0.814986852 | 0.98131485 |
| 0.315315698 | 0.233992089 | 0.81499112 | 0.98131485 |
| 0.621209356 | -0.233975938 | 0.815003659 | 0.98131485 |
| 0.372248858 | -0.233901671 | 0.815061316 | 0.98131485 |
| 2.119197955 | 0.233896114 | 0.815065631 | 0.98131485 |
| 2.673706952 | 0.233800883 | 0.815139564 | 0.98131485 |
| 0.7281019 | -0.233800249 | 0.815140056 | 0.98131485 |
| 3.229687216 | 0.233789136 | 0.815148684 | 0.98131485 |
| 2.775763804 | 0.233781916 | 0.81515429 | 0.98131485 |
| 1.549536073 | 0.233759331 | 0.815171824 | 0.98131485 |
| 1.686461202 | -0.233756707 | 0.815173861 | 0.98131485 |
| 2.091467913 | 0.233738643 | 0.815187886 | 0.98131485 |
| 0.540190003 | 0.233624724 | 0.815276332 | 0.981380972 |
| 3.233006849 | -0.233544705 | 0.815338459 | 0.981380972 |
| 0.497627586 | 0.233521118 | 0.815356773 | 0.981380972 |
| 0.226260145 | -0.233501953 | 0.815371653 | 0.981380972 |
| 0.283846691 | 0.233496286 | 0.815376054 | 0.981380972 |
| 0.109640852 | -0.233452731 | 0.815409871 | 0.981380972 |
| 0.49831261 | 0.233450276 | 0.815411777 | 0.981380972 |
| 0.362556696 | 0.233394107 | 0.815455389 | 0.981404411 |
| 1.667187629 | -0.233310988 | 0.815519927 | 0.981445247 |
| 0.279569345 | 0.233263634 | 0.815556696 | 0.981445247 |
| 0.599766832 | -0.233257141 | 0.815561737 | 0.981445247 |
| 0.084336682 | 0.233150011 | 0.815644922 | 0.9815163 |
| 0.136743846 | 0.233112559 | 0.815674003 | 0.981522245 |
| 0.58477343 | -0.233028698 | 0.815739121 | 0.981544387 |

| | | | |
|---|---|---|---|
| 2.1260785 | 0.233026682 | 0.815740686 | 0.981544387 |
| 3.231370377 | 0.232873883 | 0.815859339 | 0.981585259 |
| 0.657737641 | -0.23286335 | 0.815867519 | 0.981585259 |
| 0.35111224 | -0.232808141 | 0.815910391 | 0.981585259 |
| 0.580381148 | -0.232775355 | 0.815935851 | 0.981585259 |
| 0.95902402 | 0.232762999 | 0.815945447 | 0.981585259 |
| 0.208583244 | 0.232714204 | 0.815983339 | 0.981585259 |
| 1.594421029 | 0.232711404 | 0.815985513 | 0.981585259 |
| 0.895083851 | 0.232690365 | 0.816001852 | 0.981585259 |
| 2.074284605 | 0.232665041 | 0.816021517 | 0.981585259 |
| 1.718407949 | -0.23260328 | 0.81606948 | 0.981585259 |
| 0.242509981 | -0.232598878 | 0.816072899 | 0.981585259 |
| 3.239011882 | -0.232530949 | 0.816125652 | 0.981585259 |
| 2.028602882 | -0.232512728 | 0.816139803 | 0.981585259 |
| 0.327560321 | -0.23244833 | 0.816189815 | 0.981585259 |
| 1.639583779 | -0.232424076 | 0.816208651 | 0.981585259 |
| 0.098533697 | 0.232400871 | 0.816226673 | 0.981585259 |
| 0.388859815 | -0.232382492 | 0.816240946 | 0.981585259 |
| 0.102502559 | -0.232339724 | 0.816274162 | 0.981585259 |
| 2.791945278 | -0.232333304 | 0.816279147 | 0.981585259 |
| 1.593835706 | -0.232320949 | 0.816288742 | 0.981585259 |
| 0.43852496 | -0.232268364 | 0.816329582 | 0.981585259 |
| 3.235406646 | -0.232227356 | 0.816361431 | 0.981585259 |
| 0.522728261 | 0.232183154 | 0.816395761 | 0.981585259 |
| 1.621156079 | 0.23216632 | 0.816408836 | 0.981585259 |
| 0.746898477 | -0.232148726 | 0.816422501 | 0.981585259 |
| 0.501012438 | 0.232134382 | 0.816433641 | 0.981585259 |
| 0.256807193 | -0.232121152 | 0.816443917 | 0.981585259 |
| 0.142453697 | 0.232012666 | 0.816528176 | 0.981585259 |
| 2.068902205 | 0.231972432 | 0.816559426 | 0.981585259 |
| 3.227995158 | 0.231925673 | 0.816595744 | 0.981585259 |
| 2.66015799 | 0.231911861 | 0.816606472 | 0.981585259 |
| 0.264042678 | 0.231909282 | 0.816608475 | 0.981585259 |
| 1.12208099 | 0.231906476 | 0.816610654 | 0.981585259 |
| 0.465699543 | 0.231905462 | 0.816611442 | 0.981585259 |
| 2.078632785 | -0.231894906 | 0.816619641 | 0.981585259 |
| 0.392213619 | 0.231835591 | 0.816665712 | 0.981611616 |
| 0.557125573 | 0.231799824 | 0.816693494 | 0.98161599 |
| 0.21242154 | -0.2316672 | 0.816796509 | 0.981682364 |
| 3.231611878 | -0.231662817 | 0.816799913 | 0.981682364 |
| 0.391831144 | 0.231635476 | 0.816821151 | 0.981682364 |
| 1.042439161 | 0.231460808 | 0.81695683 | 0.981772725 |
| 0.265825237 | -0.231443158 | 0.81697054 | 0.981772725 |
| 3.239024473 | -0.23143315 | 0.816978314 | 0.981772725 |
| 2.149656739 | -0.231348122 | 0.817044364 | 0.981772725 |

| | | | |
|---|---|---|---|
| 2.678708707 | 0.231341867 | 0.817049224 | 0.981772725 |
| 2.120582667 | 0.231321426 | 0.817065102 | 0.981772725 |
| 0.157301703 | 0.231290249 | 0.817089322 | 0.981772725 |
| 0.735465379 | 0.231279624 | 0.817097575 | 0.981772725 |
| 2.761172565 | 0.231258916 | 0.817113662 | 0.981772725 |
| 1.180112405 | -0.231202891 | 0.817157184 | 0.981779216 |
| 0.61781842 | -0.231189794 | 0.817167358 | 0.981779216 |
| 1.530581023 | -0.231143933 | 0.817202985 | 0.981793008 |
| 2.053989979 | -0.23107553 | 0.817256125 | 0.981803729 |
| 2.857676071 | 0.230951684 | 0.817352338 | 0.981803729 |
| 0.068108081 | 0.230926771 | 0.817371692 | 0.981803729 |
| 2.167490834 | 0.230914026 | 0.817381594 | 0.981803729 |
| 0.271982241 | 0.230894892 | 0.817396459 | 0.981803729 |
| 2.080035853 | -0.230800584 | 0.817469727 | 0.981803729 |
| 1.622854421 | -0.230756787 | 0.817503754 | 0.981803729 |
| 0.380516933 | 0.230748704 | 0.817510034 | 0.981803729 |
| 0.282052499 | 0.230690486 | 0.817555265 | 0.981803729 |
| 3.230268904 | 0.230682987 | 0.817561092 | 0.981803729 |
| 0.095334107 | -0.230561341 | 0.817655604 | 0.981803729 |
| 0.27317828 | -0.23053115 | 0.817679061 | 0.981803729 |
| 1.239076172 | 0.230525113 | 0.817683751 | 0.981803729 |
| 1.559580493 | -0.230517326 | 0.817689802 | 0.981803729 |
| 0.763327199 | -0.230488047 | 0.817712551 | 0.981803729 |
| 0.360845878 | 0.230453537 | 0.817739364 | 0.981803729 |
| 0.148941114 | 0.230422259 | 0.817763666 | 0.981803729 |
| 3.234381031 | -0.230401026 | 0.817780164 | 0.981803729 |
| 2.087744844 | 0.230380877 | 0.817795819 | 0.981803729 |
| 2.65131805 | 0.23036605 | 0.81780734 | 0.981803729 |
| 0.154776578 | 0.230358546 | 0.817813171 | 0.981803729 |
| 0.476447227 | 0.230352874 | 0.817817578 | 0.981803729 |
| 1.121151497 | -0.23026799 | 0.817883532 | 0.981803729 |
| 2.149213556 | -0.230263763 | 0.817886817 | 0.981803729 |
| 3.227733125 | 0.23015929 | 0.817967994 | 0.981803729 |
| 0.297495996 | -0.230152162 | 0.817973533 | 0.981803729 |
| 1.248782886 | -0.230093513 | 0.818019105 | 0.981803729 |
| 1.238364346 | 0.230075597 | 0.818033027 | 0.981803729 |
| 0.572564991 | -0.230065365 | 0.818040978 | 0.981803729 |
| 3.237092179 | 0.230053307 | 0.818050347 | 0.981803729 |
| 0.099244491 | -0.230023874 | 0.818073218 | 0.981803729 |
| 1.078782849 | -0.230013916 | 0.818080956 | 0.981803729 |
| 1.179387676 | -0.229985239 | 0.81810324 | 0.981803729 |
| 0.423404951 | 0.229947743 | 0.818132377 | 0.981803729 |
| 0.249210646 | -0.229915846 | 0.818157163 | 0.981803729 |
| 0.249210646 | -0.229915846 | 0.818157163 | 0.981803729 |
| 0.249210646 | -0.229915846 | 0.818157163 | 0.981803729 |

| | | | |
|---|---|---|---|
| 0.249210646 | -0.229915846 | 0.818157163 | 0.981803729 |
| 0.553790361 | -0.229893819 | 0.81817428 | 0.981803729 |
| 1.108255994 | -0.229889258 | 0.818177824 | 0.981803729 |
| 1.106059946 | -0.229802665 | 0.818245113 | 0.981855498 |
| 0.506048143 | 0.229770326 | 0.818270244 | 0.981856675 |
| 1.689608965 | 0.229647991 | 0.818365312 | 0.981941769 |
| 2.111043643 | -0.229593251 | 0.818407852 | 0.981963833 |
| 0.80776032 | -0.229521426 | 0.818463669 | 0.981976275 |
| 0.298297517 | 0.229504583 | 0.818476759 | 0.981976275 |
| 0.650440471 | 0.229430435 | 0.818534383 | 0.981976275 |
| 3.230463804 | 0.229412131 | 0.818548608 | 0.981976275 |
| 3.237955802 | 0.229411385 | 0.818549188 | 0.981976275 |
| 0.310404473 | -0.22936479 | 0.8185854 | 0.981976275 |
| 2.143348563 | -0.229362363 | 0.818587286 | 0.981976275 |
| 1.134039224 | -0.229259475 | 0.818667249 | 0.982043223 |
| 0.510000151 | -0.22921366 | 0.818702856 | 0.982047395 |
| 0.540374232 | 0.229190662 | 0.81872073 | 0.982047395 |
| 0.471993741 | -0.229161766 | 0.818743188 | 0.982047395 |
| 2.132263338 | -0.229099942 | 0.818791238 | 0.982076057 |
| 0.563341465 | 0.228961822 | 0.81889859 | 0.982160329 |
| 0.149496008 | -0.228947382 | 0.818909813 | 0.982160329 |
| 2.695783944 | -0.228844631 | 0.818989676 | 0.982164481 |
| 3.233483317 | -0.228789747 | 0.819032336 | 0.982164481 |
| 0.474479316 | 0.228725958 | 0.819081918 | 0.982164481 |
| 0.491072576 | 0.228699663 | 0.819102357 | 0.982164481 |
| 0.113754137 | -0.228697353 | 0.819104152 | 0.982164481 |
| 1.337036019 | -0.228675647 | 0.819121024 | 0.982164481 |
| 0.178155901 | -0.228643739 | 0.819145826 | 0.982164481 |
| 1.552754447 | 0.228642266 | 0.819146971 | 0.982164481 |
| 2.141302513 | -0.228530696 | 0.819233696 | 0.982164481 |
| 1.549653315 | -0.228513998 | 0.819246675 | 0.982164481 |
| 0.502887617 | -0.228422343 | 0.819317921 | 0.982164481 |
| 2.697699846 | -0.228409837 | 0.819327643 | 0.982164481 |
| 0.714840839 | 0.228407347 | 0.819329578 | 0.982164481 |
| 0.089843393 | 0.228343449 | 0.819379249 | 0.982164481 |
| 1.362095215 | -0.228336998 | 0.819384264 | 0.982164481 |
| 0.210180738 | 0.228327327 | 0.819391782 | 0.982164481 |
| 0.436131841 | -0.228321375 | 0.819396409 | 0.982164481 |
| 0.436131841 | -0.228321375 | 0.819396409 | 0.982164481 |
| 0.436131841 | -0.228321375 | 0.819396409 | 0.982164481 |
| 0.436131841 | -0.228321375 | 0.819396409 | 0.982164481 |
| 0.44831759 | -0.228241557 | 0.819458456 | 0.982209897 |
| 2.710091302 | 0.228119496 | 0.819553344 | 0.982294672 |
| 3.236376626 | -0.228010273 | 0.819638254 | 0.982367484 |
| 3.229034955 | -0.227860641 | 0.819754582 | 0.982471044 |

| | | | |
|---|---|---|---|
| 0.183075301 | 0.227813757 | 0.819791031 | 0.982471044 |
| 1.443525304 | -0.227805883 | 0.819797153 | 0.982471044 |
| 0.28131923 | 0.227729097 | 0.81985685 | 0.982497499 |
| 1.276583887 | 0.227715326 | 0.819867557 | 0.982497499 |
| 0.156688311 | -0.227568657 | 0.819981589 | 0.982596641 |
| 1.640888977 | -0.227508623 | 0.820028265 | 0.982596641 |
| 0.320938888 | -0.227475144 | 0.820054295 | 0.982596641 |
| 0.358235643 | -0.227474749 | 0.820054602 | 0.982596641 |
| 0.567521907 | 0.227453497 | 0.820071126 | 0.982596641 |
| 0.26775023 | 0.227372846 | 0.820133833 | 0.982613065 |
| 3.233546156 | -0.227347367 | 0.820153643 | 0.982613065 |
| 0.252993872 | 0.227334156 | 0.820163916 | 0.982613065 |
| 2.659312416 | 0.227311535 | 0.820181504 | 0.982613065 |
| 0.485683802 | -0.227268502 | 0.820214964 | 0.982624198 |
| 2.116223607 | -0.227151847 | 0.820305669 | 0.982680184 |
| 0.147318759 | 0.227136624 | 0.820317506 | 0.982680184 |
| 0.595383555 | 0.227115148 | 0.820334205 | 0.982680184 |
| 1.277465418 | 0.227023728 | 0.820405292 | 0.982736384 |
| 1.557891674 | -0.226927792 | 0.820479891 | 0.982796789 |
| 1.580518494 | 0.226781154 | 0.820593919 | 0.982904417 |
| 2.132066088 | 0.226708392 | 0.820650501 | 0.982926737 |
| 0.375894684 | -0.226695015 | 0.820660904 | 0.982926737 |
| 2.143827788 | -0.226616879 | 0.820721666 | 0.982970557 |
| 3.239853698 | 0.226565406 | 0.820761695 | 0.982989543 |
| 0.450085669 | -0.226471056 | 0.820835069 | 0.983033936 |
| 0.286050627 | 0.226426981 | 0.820869345 | 0.983033936 |
| 0.552529667 | 0.226367508 | 0.820915597 | 0.983033936 |
| 0.172352963 | 0.226322559 | 0.820950554 | 0.983033936 |
| 0.204998881 | -0.226304118 | 0.820964896 | 0.983033936 |
| 0.197669054 | -0.22630326 | 0.820965563 | 0.983033936 |
| 0.449668509 | -0.226277296 | 0.820985756 | 0.983033936 |
| 0.20146807 | 0.226269026 | 0.820992187 | 0.983033936 |
| 0.445624747 | -0.226189048 | 0.821054389 | 0.983079463 |
| 1.208860096 | -0.226143085 | 0.821090136 | 0.983093313 |
| 1.62708043 | 0.226071228 | 0.821146022 | 0.983118196 |
| 0.071404035 | 0.226013823 | 0.821190669 | 0.983118196 |
| 1.739052351 | 0.225944687 | 0.821244441 | 0.983118196 |
| 0.191871984 | 0.225923206 | 0.821261149 | 0.983118196 |
| 0.21592508 | 0.22590036 | 0.821278917 | 0.983118196 |
| 0.490692077 | 0.225897584 | 0.821281077 | 0.983118196 |
| 0.069938203 | -0.22586799 | 0.821304095 | 0.983118196 |
| 0.259857094 | -0.225850782 | 0.821317479 | 0.983118196 |
| 0.291756716 | -0.22583511 | 0.821329668 | 0.983118196 |
| 0.255798761 | 0.225805474 | 0.82135272 | 0.983118196 |
| 0.360818624 | 0.225689577 | 0.821442866 | 0.983197151 |

| | | | |
|---|---|---|---|
| 1.61706049 | 0.225653334 | 0.821471056 | 0.983201949 |
| 0.117614918 | -0.225526721 | 0.821569541 | 0.983248788 |
| 0.139172222 | -0.225503749 | 0.821587409 | 0.983248788 |
| 0.334094466 | -0.225456716 | 0.821623994 | 0.983248788 |
| 1.307895601 | -0.225446343 | 0.821632063 | 0.983248788 |
| 1.323490911 | 0.225441864 | 0.821635547 | 0.983248788 |
| 3.237683221 | -0.225416482 | 0.821655291 | 0.983248788 |
| 0.070293816 | -0.225333407 | 0.821719913 | 0.983297178 |
| 0.777271392 | -0.225289066 | 0.821754405 | 0.983299766 |
| 2.656937327 | 0.225232847 | 0.821798137 | 0.983299766 |
| 0.792142513 | -0.225225024 | 0.821804223 | 0.983299766 |
| 0.115755222 | -0.225166008 | 0.821850132 | 0.983299766 |
| 1.221069716 | 0.225132253 | 0.821876391 | 0.983299766 |
| 0.378403825 | -0.225117213 | 0.82188809 | 0.983299766 |
| 0.276018135 | 0.225100563 | 0.821901043 | 0.983299766 |
| 1.59224537 | -0.225060119 | 0.821932505 | 0.983299766 |
| 0.284999298 | 0.225018307 | 0.821965032 | 0.983299766 |
| 2.657632326 | -0.224996569 | 0.821981943 | 0.983299766 |
| 0.152072984 | 0.224988646 | 0.821988107 | 0.983299766 |
| 0.670221717 | -0.224872493 | 0.822078469 | 0.983356361 |
| 0.335315826 | -0.224845024 | 0.822099838 | 0.983356361 |
| 0.114794724 | 0.224815088 | 0.822123128 | 0.983356361 |
| 0.456818196 | -0.224803477 | 0.822132161 | 0.983356361 |
| 0.201101555 | -0.224755163 | 0.822169749 | 0.983369579 |
| 1.077422365 | -0.224727094 | 0.822191585 | 0.983369579 |
| 0.572766659 | -0.224521884 | 0.82235124 | 0.983485352 |
| 3.230299746 | -0.224500036 | 0.822368239 | 0.983485352 |
| 0.457668386 | -0.224447805 | 0.822408877 | 0.983485352 |
| 2.061615387 | -0.224399144 | 0.822446737 | 0.983485352 |
| 1.683460239 | -0.224380851 | 0.82246097 | 0.983485352 |
| 0.626860121 | -0.224368374 | 0.822470678 | 0.983485352 |
| 0.502323096 | -0.224360157 | 0.822477071 | 0.983485352 |
| 0.15377592 | -0.224353954 | 0.822481897 | 0.983485352 |
| 0.316009834 | -0.224297297 | 0.82252598 | 0.983488196 |
| 0.440868843 | 0.224241931 | 0.822569058 | 0.983488196 |
| 0.342772932 | 0.224225249 | 0.822582038 | 0.983488196 |
| 1.294601072 | -0.224195066 | 0.822605522 | 0.983488196 |
| 0.128705785 | 0.224184812 | 0.822613501 | 0.983488196 |
| 0.689981051 | 0.224137094 | 0.82265063 | 0.983488196 |
| 1.631621957 | -0.224052846 | 0.822716183 | 0.983488196 |
| 1.591659092 | 0.224022204 | 0.822740026 | 0.983488196 |
| 0.549306322 | -0.223992059 | 0.822763482 | 0.983488196 |
| 2.672801015 | 0.223955807 | 0.822791691 | 0.983488196 |
| 3.229645366 | 0.223936116 | 0.822807013 | 0.983488196 |
| 0.60668009 | -0.223911311 | 0.822826314 | 0.983488196 |

| | | | |
|---|---|---|---|
| 0.318896969 | 0.223901712 | 0.822833783 | 0.983488196 |
| 0.349517191 | 0.223833089 | 0.822887182 | 0.983488196 |
| 0.436601819 | 0.223809619 | 0.822905445 | 0.983488196 |
| 0.203781973 | 0.223781308 | 0.822927475 | 0.983488196 |
| 1.611077688 | 0.223717061 | 0.82297747 | 0.983488196 |
| 2.678083448 | 0.22370881 | 0.822983891 | 0.983488196 |
| 0.251178611 | -0.223674247 | 0.823010786 | 0.983488196 |
| 0.621238349 | -0.22366384 | 0.823018885 | 0.983488196 |
| 3.227798852 | 0.223609855 | 0.823060894 | 0.983488196 |
| 0.629239803 | 0.223562285 | 0.823097913 | 0.983488196 |
| 0.674656662 | -0.22352152 | 0.823129636 | 0.983488196 |
| 0.276702313 | -0.223517435 | 0.823132815 | 0.983488196 |
| 1.046544539 | -0.223420081 | 0.823208577 | 0.983488196 |
| 0.600221653 | -0.223404391 | 0.823220787 | 0.983488196 |
| 1.130531387 | -0.2233994 | 0.823224671 | 0.983488196 |
| 0.211986607 | -0.223385002 | 0.823235876 | 0.983488196 |
| 2.549468016 | -0.223345073 | 0.82326695 | 0.983488196 |
| 3.229092267 | 0.223338584 | 0.823272 | 0.983488196 |
| 0.283284265 | -0.223335151 | 0.823274671 | 0.983488196 |
| 0.237928195 | -0.223326153 | 0.823281674 | 0.983488196 |
| 0.699037341 | -0.223301054 | 0.823301207 | 0.983488196 |
| 1.206064363 | -0.223291117 | 0.82330894 | 0.983488196 |
| 1.121027685 | 0.2232629 | 0.8233309 | 0.983488196 |
| 1.662451782 | 0.223167254 | 0.823405337 | 0.983511795 |
| 0.497069876 | 0.223154481 | 0.823415278 | 0.983511795 |
| 2.090630289 | 0.223039038 | 0.823505124 | 0.983511795 |
| 1.083025354 | -0.22290839 | 0.823606806 | 0.983511795 |
| 0.582517213 | -0.222866141 | 0.823639689 | 0.983511795 |
| 1.587727367 | -0.222817084 | 0.823677871 | 0.983511795 |
| 1.140407922 | -0.222811428 | 0.823682273 | 0.983511795 |
| 2.665232812 | -0.222752185 | 0.823728384 | 0.983511795 |
| 3.236458095 | 0.222737838 | 0.823739551 | 0.983511795 |
| 3.233676928 | -0.222736576 | 0.823740533 | 0.983511795 |
| 0.164490442 | -0.222719177 | 0.823754075 | 0.983511795 |
| 0.11562907 | 0.222667653 | 0.823794179 | 0.983511795 |
| 0.400142182 | -0.222651971 | 0.823806385 | 0.983511795 |
| 0.243062842 | 0.222633303 | 0.823820915 | 0.983511795 |
| 0.587017009 | 0.222632434 | 0.823821591 | 0.983511795 |
| 1.097870389 | -0.222630946 | 0.823822749 | 0.983511795 |
| 0.631236897 | -0.222529461 | 0.823901742 | 0.983511795 |
| 3.229589891 | -0.222525114 | 0.823905125 | 0.983511795 |
| 0.289676921 | -0.222465008 | 0.82395191 | 0.983511795 |
| 0.687896337 | -0.222429345 | 0.82397967 | 0.983511795 |
| 3.234092305 | 0.222402448 | 0.824000606 | 0.983511795 |
| 0.595551062 | -0.222399011 | 0.824003282 | 0.983511795 |

| | | | |
| --- | --- | --- | --- |
| 1.157199977 | -0.222388436 | 0.824011513 | 0.983511795 |
| 0.099438105 | -0.222361236 | 0.824032685 | 0.983511795 |
| 2.640771748 | -0.222343356 | 0.824046604 | 0.983511795 |
| 1.559918637 | -0.222338222 | 0.8240506 | 0.983511795 |
| 1.591027617 | 0.222331272 | 0.82405601 | 0.983511795 |
| 3.238282865 | -0.222322978 | 0.824062466 | 0.983511795 |
| 0.154732051 | -0.222310247 | 0.824072376 | 0.983511795 |
| 0.585631928 | 0.222305139 | 0.824076352 | 0.983511795 |
| 0.411862718 | 0.22213927 | 0.824205469 | 0.98354882 |
| 0.110744029 | -0.222137052 | 0.824207195 | 0.98354882 |
| 0.561084119 | 0.222024199 | 0.824295045 | 0.98354882 |
| 3.235283744 | -0.222001889 | 0.824312413 | 0.98354882 |
| 1.56632248 | 0.221948412 | 0.824354043 | 0.98354882 |
| 3.235732374 | 0.221785564 | 0.824480818 | 0.98354882 |
| 2.115393149 | -0.22177753 | 0.824487073 | 0.98354882 |
| 0.092396137 | 0.221728565 | 0.824525192 | 0.98354882 |
| 0.529135694 | 0.221724526 | 0.824528337 | 0.98354882 |
| 1.124775879 | -0.221574111 | 0.824645438 | 0.98354882 |
| 0.136691171 | 0.221563111 | 0.824654002 | 0.98354882 |
| 2.669285254 | 0.221450603 | 0.824741595 | 0.98354882 |
| 2.706156651 | 0.221439389 | 0.824750325 | 0.98354882 |
| 0.223183114 | -0.221439198 | 0.824750474 | 0.98354882 |
| 1.192438611 | -0.221436955 | 0.82475222 | 0.98354882 |
| 3.232899736 | -0.221406222 | 0.824776148 | 0.98354882 |
| 0.344182468 | 0.221375048 | 0.824800419 | 0.98354882 |
| 0.110025112 | 0.221351746 | 0.824818561 | 0.98354882 |
| 0.316199694 | 0.221325164 | 0.824839258 | 0.98354882 |
| 0.321857557 | 0.221321603 | 0.82484203 | 0.98354882 |
| 2.74896939 | 0.22121442 | 0.824925482 | 0.98354882 |
| 2.74896939 | 0.22121442 | 0.824925482 | 0.98354882 |
| 2.74896939 | 0.22121442 | 0.824925482 | 0.98354882 |
| 2.74896939 | 0.22121442 | 0.824925482 | 0.98354882 |
| 2.171596064 | -0.221211624 | 0.824927659 | 0.98354882 |
| 0.272372933 | 0.221207409 | 0.824930941 | 0.98354882 |
| 0.096198425 | -0.221160502 | 0.824967462 | 0.98354882 |
| 0.473208942 | -0.221133293 | 0.824988648 | 0.98354882 |
| 1.593181524 | 0.221119016 | 0.824999764 | 0.98354882 |
| 0.159529943 | 0.221113288 | 0.825004224 | 0.98354882 |
| 1.265654941 | 0.221113117 | 0.825004357 | 0.98354882 |
| 1.095508654 | 0.221113066 | 0.825004397 | 0.98354882 |
| 0.995391742 | -0.221038943 | 0.82506211 | 0.98354882 |
| 0.360990431 | 0.221002119 | 0.825090783 | 0.98354882 |
| 0.446999691 | 0.221000643 | 0.825091932 | 0.98354882 |
| 2.151190621 | 0.220919471 | 0.825155137 | 0.98354882 |
| 1.285639176 | 0.220837607 | 0.82521888 | 0.98354882 |

| | | | |
|---|---|---|---|
| 0.146468396 | 0.220830099 | 0.825224726 | 0.98354882 |
| 0.418935016 | -0.220817297 | 0.825234695 | 0.98354882 |
| 0.468323522 | 0.220794923 | 0.825252117 | 0.98354882 |
| 0.479352575 | 0.220783518 | 0.825260998 | 0.98354882 |
| 0.67014059 | 0.220783247 | 0.825261208 | 0.98354882 |
| 0.73105492 | 0.220781565 | 0.825262519 | 0.98354882 |
| 2.078501748 | -0.22073372 | 0.825299774 | 0.98354882 |
| 0.953948695 | 0.22073358 | 0.825299883 | 0.98354882 |
| 2.150051971 | -0.220679757 | 0.825341795 | 0.98354882 |
| 1.52832971 | 0.220540357 | 0.825450346 | 0.98354882 |
| 0.2784906 | -0.220538841 | 0.825451526 | 0.98354882 |
| 2.095306773 | 0.220504674 | 0.825478133 | 0.98354882 |
| 1.611451412 | -0.220503265 | 0.82547923 | 0.98354882 |
| 2.669633249 | -0.220498148 | 0.825483215 | 0.98354882 |
| 0.832051843 | 0.220485552 | 0.825493024 | 0.98354882 |
| 1.686508864 | 0.220412313 | 0.825550057 | 0.98354882 |
| 1.518914503 | 0.22039902 | 0.825560408 | 0.98354882 |
| 0.19652622 | 0.220385632 | 0.825570834 | 0.98354882 |
| 1.13010628 | 0.220341396 | 0.825605283 | 0.98354882 |
| 0.20998074 | 0.220339695 | 0.825606608 | 0.98354882 |
| 0.351861148 | 0.220296854 | 0.82563997 | 0.98354882 |
| 0.182535591 | 0.220290382 | 0.82564501 | 0.98354882 |
| 2.063692951 | -0.220289082 | 0.825646022 | 0.98354882 |
| 0.227005601 | 0.220265222 | 0.825664604 | 0.98354882 |
| 0.181882495 | -0.220237101 | 0.825686503 | 0.98354882 |
| 2.811446727 | 0.220145981 | 0.825757465 | 0.98354882 |
| 1.138099568 | -0.220064187 | 0.825821166 | 0.98354882 |
| 2.962912924 | 0.22005552 | 0.825827916 | 0.98354882 |
| 0.412045267 | -0.220033613 | 0.825844977 | 0.98354882 |
| 0.234878756 | -0.220018593 | 0.825856674 | 0.98354882 |
| 1.645254571 | -0.22001855 | 0.825856707 | 0.98354882 |
| 0.359196638 | -0.21997323 | 0.825892004 | 0.98354882 |
| 0.352806576 | 0.219971462 | 0.825893381 | 0.98354882 |
| 0.409661827 | 0.219967684 | 0.825896323 | 0.98354882 |
| 1.55928531 | 0.219919483 | 0.825933863 | 0.98354882 |
| 0.701721641 | -0.219914926 | 0.825937411 | 0.98354882 |
| 0.273280388 | 0.219913785 | 0.825938301 | 0.98354882 |
| 0.088277144 | 0.219888851 | 0.825957719 | 0.98354882 |
| 1.116905843 | 0.219846846 | 0.825990435 | 0.98354882 |
| 0.558394661 | -0.219844462 | 0.825992291 | 0.98354882 |
| 0.123692934 | 0.219841939 | 0.825994256 | 0.98354882 |
| 0.297024951 | 0.219790958 | 0.826033962 | 0.983567294 |
| 2.110776297 | 0.219706377 | 0.826099838 | 0.983616927 |
| 0.231749219 | 0.21959755 | 0.8261846 | 0.983656659 |
| 0.336115956 | 0.219565004 | 0.826209949 | 0.983656659 |

| | | | |
|---|---|---|---|
| 0.300744571 | 0.219483574 | 0.826273374 | 0.983656659 |
| 0.401727849 | -0.219459798 | 0.826291893 | 0.983656659 |
| 3.233327154 | -0.219457528 | 0.826293661 | 0.983656659 |
| 1.201286689 | -0.219441599 | 0.826306068 | 0.983656659 |
| 0.106058423 | 0.219429091 | 0.826315811 | 0.983656659 |
| 0.237163592 | 0.219415041 | 0.826326754 | 0.983656659 |
| 0.407649114 | -0.219367417 | 0.826363849 | 0.98366027 |
| 0.194542387 | 0.219335282 | 0.82638888 | 0.98366027 |
| 1.16867481 | -0.219308033 | 0.826410105 | 0.98366027 |
| 0.520955784 | 0.219283216 | 0.826429435 | 0.98366027 |
| 0.360037817 | 0.219248903 | 0.826456163 | 0.98366027 |
| 0.105907077 | -0.219224785 | 0.826474949 | 0.98366027 |
| 2.092178538 | 0.219179114 | 0.826510525 | 0.983673817 |
| 0.594600057 | 0.219142501 | 0.826539045 | 0.983674215 |
| 0.67794192 | -0.219090065 | 0.82657989 | 0.983674215 |
| 1.588097458 | 0.219085505 | 0.826583442 | 0.983674215 |
| 3.230774524 | 0.219053492 | 0.826608379 | 0.9836751 |
| 1.548913717 | -0.218992114 | 0.826656191 | 0.983677042 |
| 0.327499824 | 0.218940181 | 0.826696646 | 0.983677042 |
| 3.236647478 | 0.218911065 | 0.826719327 | 0.983677042 |
| 1.530028051 | -0.218903879 | 0.826724925 | 0.983677042 |
| 1.658549458 | 0.218896105 | 0.826730981 | 0.983677042 |
| 0.820087087 | -0.218861589 | 0.826757869 | 0.983680248 |
| 2.740667724 | 0.218702521 | 0.826881785 | 0.983742638 |
| 0.443162326 | -0.218640009 | 0.826930484 | 0.983742638 |
| 0.563629735 | -0.218557794 | 0.826994533 | 0.983742638 |
| 0.693020779 | -0.218556437 | 0.82699559 | 0.983742638 |
| 1.660646094 | -0.218542498 | 0.82700645 | 0.983742638 |
| 0.369131509 | -0.218531206 | 0.827015247 | 0.983742638 |
| 0.493149706 | 0.218499407 | 0.827040021 | 0.983742638 |
| 2.680945242 | -0.218494128 | 0.827044133 | 0.983742638 |
| 0.155561771 | 0.218468939 | 0.827063757 | 0.983742638 |
| 0.241541016 | -0.218420449 | 0.827101534 | 0.983742638 |
| 0.184429597 | 0.218414057 | 0.827106514 | 0.983742638 |
| 0.19925418 | -0.218410759 | 0.827109083 | 0.983742638 |
| 1.122139117 | -0.218369346 | 0.827141347 | 0.983742638 |
| 0.406760501 | 0.218342784 | 0.827162042 | 0.983742638 |
| 0.304517667 | -0.218328411 | 0.827173239 | 0.983742638 |
| 0.571948372 | -0.218264924 | 0.827222702 | 0.983746286 |
| 2.092627891 | 0.218262363 | 0.827224698 | 0.983746286 |
| 2.14821388 | 0.218206072 | 0.827268554 | 0.983769666 |
| 1.175030208 | -0.218162021 | 0.827302875 | 0.983781706 |
| 0.34886401 | 0.218124476 | 0.827332128 | 0.983787718 |
| 2.118731821 | -0.218009481 | 0.827421724 | 0.983864113 |
| 0.110818377 | -0.217951504 | 0.827466898 | 0.983864113 |

| | | | |
|---|---|---|---|
| 3.230917078 | 0.217948845 | 0.827468969 | 0.983864113 |
| 0.156082004 | 0.217850002 | 0.827545984 | 0.98392691 |
| 0.467684524 | -0.217766404 | 0.827611122 | 0.983950311 |
| 2.742860427 | -0.217741698 | 0.827630373 | 0.983950311 |
| 3.233833904 | -0.217731566 | 0.827638267 | 0.983950311 |
| 0.348420911 | 0.217662952 | 0.827691732 | 0.9839851 |
| 3.23860483 | -0.21753937 | 0.827788029 | 0.983989949 |
| 1.009007543 | 0.217501513 | 0.827817528 | 0.983989949 |
| 2.126130806 | 0.217473063 | 0.827839698 | 0.983989949 |
| 3.230465064 | -0.217461025 | 0.827849078 | 0.983989949 |
| 0.180397518 | 0.217435693 | 0.827868817 | 0.983989949 |
| 2.129718016 | 0.217426941 | 0.827875638 | 0.983989949 |
| 2.183541839 | -0.217375033 | 0.827916087 | 0.983989949 |
| 1.138550304 | -0.217321174 | 0.827958057 | 0.983989949 |
| 0.079049588 | 0.217319449 | 0.827959401 | 0.983989949 |
| 3.229353823 | 0.217302465 | 0.827972636 | 0.983989949 |
| 0.364701402 | -0.217292367 | 0.827980505 | 0.983989949 |
| 0.728132129 | -0.217229767 | 0.828029288 | 0.983989949 |
| 1.218203302 | -0.217229671 | 0.828029363 | 0.983989949 |
| 0.402051546 | 0.217222907 | 0.828034633 | 0.983989949 |
| 0.253064924 | -0.21717872 | 0.828069068 | 0.983992927 |
| 2.818526877 | 0.217145169 | 0.828095214 | 0.983992927 |
| 0.451881295 | -0.21712139 | 0.828113745 | 0.983992927 |
| 1.620709465 | -0.217095467 | 0.828133946 | 0.983992927 |
| 3.238317486 | -0.217046272 | 0.828172284 | 0.984009724 |
| 0.733612304 | 0.216980239 | 0.828223745 | 0.984031501 |
| 0.471598144 | -0.216939241 | 0.828255696 | 0.984031501 |
| 0.468088539 | -0.216890255 | 0.828293873 | 0.984031501 |
| 3.227879737 | 0.216796029 | 0.828367306 | 0.984031501 |
| 2.117891874 | -0.216757013 | 0.828397714 | 0.984031501 |
| 0.117288275 | -0.216699279 | 0.82844271 | 0.984031501 |
| 2.159605042 | -0.216645924 | 0.828484293 | 0.984031501 |
| 0.145611096 | 0.216634474 | 0.828493217 | 0.984031501 |
| 0.380094713 | -0.216525823 | 0.828577898 | 0.984031501 |
| 0.286168827 | -0.216462342 | 0.828627376 | 0.984031501 |
| 0.280191795 | 0.216432941 | 0.828650292 | 0.984031501 |
| 0.325973385 | -0.216415904 | 0.82866357 | 0.984031501 |
| 1.601456458 | 0.216366284 | 0.828702245 | 0.984031501 |
| 2.102034809 | 0.216340841 | 0.828722076 | 0.984031501 |
| 0.694083408 | -0.216292348 | 0.828759873 | 0.984031501 |
| 0.08865981 | -0.216246197 | 0.828795845 | 0.984031501 |
| 3.231813402 | 0.216220368 | 0.828815978 | 0.984031501 |
| 2.108004699 | -0.216204348 | 0.828828465 | 0.984031501 |
| 0.130679307 | 0.216167587 | 0.828857118 | 0.984031501 |
| 1.598913063 | 0.216152755 | 0.828868679 | 0.984031501 |

| | | | |
| --- | --- | --- | --- |
| 2.096424882 | -0.216115211 | 0.828897943 | 0.984031501 |
| 0.197784042 | -0.216104996 | 0.828905905 | 0.984031501 |
| 1.59352911 | 0.216045864 | 0.828951998 | 0.984031501 |
| 0.140187369 | -0.216030946 | 0.828963626 | 0.984031501 |
| 2.68115462 | -0.216018626 | 0.828973229 | 0.984031501 |
| 0.632069029 | -0.216015332 | 0.828975797 | 0.984031501 |
| 0.241258932 | 0.215994835 | 0.828991773 | 0.984031501 |
| 0.694301134 | -0.215991401 | 0.82899445 | 0.984031501 |
| 0.6795323 | 0.215945721 | 0.829030058 | 0.984031501 |
| 0.192799935 | -0.21590916 | 0.829058557 | 0.984031501 |
| 0.50285954 | -0.215901086 | 0.829064851 | 0.984031501 |
| 0.350644711 | -0.215899612 | 0.829065999 | 0.984031501 |
| 2.729513542 | -0.215882361 | 0.829079447 | 0.984031501 |
| 2.700757556 | -0.215874812 | 0.829085331 | 0.984031501 |
| 0.806781349 | 0.215798432 | 0.829144871 | 0.984031501 |
| 1.563549944 | -0.215761194 | 0.829173899 | 0.984031501 |
| 0.309582429 | -0.215751806 | 0.829181217 | 0.984031501 |
| 3.241646417 | 0.215741169 | 0.829189509 | 0.984031501 |
| 0.836084566 | -0.215726363 | 0.829201051 | 0.984031501 |
| 2.708668165 | -0.215712155 | 0.829212126 | 0.984031501 |
| 0.16011643 | 0.215656616 | 0.829255421 | 0.984031501 |
| 1.615633153 | 0.215635632 | 0.829271779 | 0.984031501 |
| 0.503054507 | 0.215621264 | 0.82928298 | 0.984031501 |
| 0.792394006 | 0.215617101 | 0.829286225 | 0.984031501 |
| 0.206870015 | -0.21559539 | 0.82930315 | 0.984031501 |
| 0.138335224 | 0.215594383 | 0.829303935 | 0.984031501 |
| 0.946121406 | -0.215550895 | 0.829337836 | 0.984039425 |
| 0.647238031 | 0.215523723 | 0.829359018 | 0.984039425 |
| 2.155250676 | -0.215471359 | 0.82939984 | 0.984042161 |
| 0.436656365 | 0.215424622 | 0.829436275 | 0.984042161 |
| 0.119399949 | -0.215371975 | 0.829477318 | 0.984042161 |
| 2.055629239 | 0.215359704 | 0.829486884 | 0.984042161 |
| 0.286070869 | 0.2153411 | 0.829501388 | 0.984042161 |
| 1.161927361 | 0.215334489 | 0.829506542 | 0.984042161 |
| 0.602671158 | -0.215226379 | 0.829590826 | 0.984113433 |
| 2.028214624 | -0.215160754 | 0.829641988 | 0.984123578 |
| 0.1486798 | 0.215153315 | 0.829647787 | 0.984123578 |
| 3.231257738 | -0.215086109 | 0.829700184 | 0.984140406 |
| 3.239107679 | 0.215073024 | 0.829710385 | 0.984140406 |
| 1.212215524 | -0.215010539 | 0.829759102 | 0.984169478 |
| 0.2246148 | 0.214895436 | 0.829848844 | 0.984247208 |
| 0.230649357 | -0.214837823 | 0.829893763 | 0.984271772 |
| 2.108066554 | 0.214786807 | 0.829933539 | 0.984281423 |
| 0.672194414 | 0.21471123 | 0.829992467 | 0.984281423 |
| 0.751880831 | -0.214675238 | 0.83002053 | 0.984281423 |

| | | | |
|---|---|---|---|
| 2.659365173 | -0.214675055 | 0.830020673 | 0.984281423 |
| 1.166975988 | -0.21464349 | 0.830045284 | 0.984281423 |
| 0.476600662 | 0.214601386 | 0.830078113 | 0.984281423 |
| 0.141368917 | 0.21459439 | 0.830083568 | 0.984281423 |
| 1.447490171 | -0.214578996 | 0.830095571 | 0.984281423 |
| 0.526706429 | -0.214514358 | 0.830145972 | 0.984287789 |
| 0.602536847 | 0.214510016 | 0.830149357 | 0.984287789 |
| 3.227655503 | 0.214399835 | 0.830235271 | 0.984350704 |
| 0.245764158 | 0.214379866 | 0.830250841 | 0.984350704 |
| 0.815399785 | 0.214308708 | 0.830306328 | 0.984382389 |
| 3.234965562 | -0.214283495 | 0.830325989 | 0.984382389 |
| 0.175848467 | 0.214187269 | 0.830401023 | 0.984442641 |
| 0.092984432 | -0.214071913 | 0.830490978 | 0.984502243 |
| 1.480882118 | -0.21399296 | 0.830552547 | 0.984502243 |
| 0.078864707 | -0.213965067 | 0.830574299 | 0.984502243 |
| 0.226718007 | -0.213949466 | 0.830586465 | 0.984502243 |
| 2.672710387 | 0.213940097 | 0.830593771 | 0.984502243 |
| 0.42097803 | -0.213936489 | 0.830596585 | 0.984502243 |
| 0.185424105 | 0.213883136 | 0.830638191 | 0.984508338 |
| 3.226989087 | 0.213863162 | 0.830653768 | 0.984508338 |
| 2.660654911 | 0.213750106 | 0.830741935 | 0.984508338 |
| 0.273297369 | 0.213712819 | 0.830771014 | 0.984508338 |
| 2.710232088 | 0.213690182 | 0.830788668 | 0.984508338 |
| 0.641074779 | -0.213671676 | 0.830803101 | 0.984508338 |
| 1.737639775 | 0.213610466 | 0.830850837 | 0.984508338 |
| 0.782833008 | -0.213576155 | 0.830877596 | 0.984508338 |
| 0.530541379 | 0.213557281 | 0.830892316 | 0.984508338 |
| 0.08003378 | 0.213554025 | 0.830894855 | 0.984508338 |
| 2.72257282 | 0.213545529 | 0.830901481 | 0.984508338 |
| 2.103238684 | -0.213504272 | 0.830933657 | 0.984508338 |
| 1.702504073 | 0.213466987 | 0.830962736 | 0.984508338 |
| 0.363515395 | 0.213437221 | 0.830985951 | 0.984508338 |
| 0.353854355 | -0.213429664 | 0.830991845 | 0.984508338 |
| 3.23315925 | -0.213377465 | 0.831032556 | 0.984508338 |
| 0.638269724 | 0.213375174 | 0.831034343 | 0.984508338 |
| 1.298895018 | -0.213341333 | 0.831060736 | 0.984508338 |
| 0.389618674 | -0.21332551 | 0.831073077 | 0.984508338 |
| 2.697042136 | -0.213296954 | 0.831095349 | 0.984508338 |
| 0.6659099 | -0.213152771 | 0.831207805 | 0.984508338 |
| 0.731766646 | 0.213127859 | 0.831227236 | 0.984508338 |
| 1.188225104 | 0.21311994 | 0.831233412 | 0.984508338 |
| 0.639432341 | 0.213079619 | 0.831264861 | 0.984508338 |
| 2.710133891 | 0.213051484 | 0.831286806 | 0.984508338 |
| 0.771700696 | 0.213020527 | 0.831310952 | 0.984508338 |
| 0.102566445 | 0.213019007 | 0.831312138 | 0.984508338 |

| | | | |
|---|---|---|---|
| 0.433311026 | 0.212996278 | 0.831329866 | 0.984508338 |
| 2.682429072 | 0.212933102 | 0.831379143 | 0.984508338 |
| 0.566851284 | -0.21289895 | 0.831405781 | 0.984508338 |
| 2.758884658 | 0.212898546 | 0.831406097 | 0.984508338 |
| 0.244210035 | 0.212886323 | 0.831415631 | 0.984508338 |
| 2.146302545 | -0.212874955 | 0.831424498 | 0.984508338 |
| 0.376742134 | -0.212823573 | 0.831464577 | 0.984508338 |
| 0.527921409 | 0.212819152 | 0.831468025 | 0.984508338 |
| 0.557838361 | 0.212812204 | 0.831473444 | 0.984508338 |
| 2.690771722 | -0.212753686 | 0.83151909 | 0.984517647 |
| 0.107948814 | 0.212726282 | 0.831540466 | 0.984517647 |
| 0.23639668 | 0.212657008 | 0.831594502 | 0.984517647 |
| 0.631497879 | -0.21252037 | 0.831701087 | 0.984517647 |
| 3.230800242 | 0.212514931 | 0.831705331 | 0.984517647 |
| 0.236903699 | -0.2124818 | 0.831731175 | 0.984517647 |
| 1.56030542 | -0.212450152 | 0.831755863 | 0.984517647 |
| 0.573954972 | -0.212435819 | 0.831767044 | 0.984517647 |
| 2.138376568 | 0.212401306 | 0.831793967 | 0.984517647 |
| 0.326767787 | -0.212384429 | 0.831807133 | 0.984517647 |
| 0.281546969 | -0.212307589 | 0.831867075 | 0.984517647 |
| 1.130229555 | 0.212269251 | 0.831896983 | 0.984517647 |
| 1.624821769 | 0.212244499 | 0.831916292 | 0.984517647 |
| 1.587598258 | -0.212243864 | 0.831916788 | 0.984517647 |
| 2.726056125 | 0.212243283 | 0.831917241 | 0.984517647 |
| 2.700214373 | 0.212172738 | 0.831972275 | 0.984517647 |
| 3.236672344 | -0.212093812 | 0.832033848 | 0.984517647 |
| 3.233247928 | -0.212051878 | 0.832066561 | 0.984517647 |
| 1.191004629 | -0.21202828 | 0.832084972 | 0.984517647 |
| 3.230788607 | 0.211989939 | 0.832114883 | 0.984517647 |
| 2.131926832 | 0.211988888 | 0.832115703 | 0.984517647 |
| 0.597617198 | 0.21195829 | 0.832139575 | 0.984517647 |
| 0.510175047 | 0.211949064 | 0.832146773 | 0.984517647 |
| 0.465002857 | -0.211917544 | 0.832171363 | 0.984517647 |
| 3.239640006 | 0.211894974 | 0.832188972 | 0.984517647 |
| 1.664742327 | 0.211892509 | 0.832190895 | 0.984517647 |
| 0.815138565 | 0.211885654 | 0.832196243 | 0.984517647 |
| 0.435219064 | -0.211880773 | 0.832200051 | 0.984517647 |
| 0.707653333 | 0.211848502 | 0.832225228 | 0.984517647 |
| 3.227523545 | -0.211824642 | 0.832243843 | 0.984517647 |
| 2.673540188 | -0.211821412 | 0.832246363 | 0.984517647 |
| 2.087349972 | 0.211808837 | 0.832256174 | 0.984517647 |
| 0.350356742 | 0.211637177 | 0.832390103 | 0.984635369 |
| 0.879429942 | 0.211619206 | 0.832404125 | 0.984635369 |
| 2.712793481 | 0.211524547 | 0.83247798 | 0.984663086 |
| 2.669981284 | 0.211442492 | 0.832542002 | 0.984663086 |

| | | | |
|---|---|---|---|
| 0.855964344 | -0.211397861 | 0.832576826 | 0.984663086 |
| 0.21187362 | 0.211327698 | 0.832631571 | 0.984663086 |
| 1.709878618 | -0.211315248 | 0.832641285 | 0.984663086 |
| 1.178988899 | -0.211263463 | 0.832681692 | 0.984663086 |
| 2.074551943 | 0.211260239 | 0.832684208 | 0.984663086 |
| 0.237642047 | 0.211246307 | 0.832695079 | 0.984663086 |
| 0.425484962 | 0.211220069 | 0.832715552 | 0.984663086 |
| 1.6026972 | -0.211186247 | 0.832741942 | 0.984663086 |
| 0.332757767 | -0.21117295 | 0.832752317 | 0.984663086 |
| 0.255769517 | 0.211144117 | 0.832774816 | 0.984663086 |
| 0.19407048 | -0.21112735 | 0.832787899 | 0.984663086 |
| 0.676772147 | 0.211058541 | 0.832841591 | 0.984663086 |
| 1.561308201 | 0.211045081 | 0.832852094 | 0.984663086 |
| 0.367180639 | 0.2110417 | 0.832854732 | 0.984663086 |
| 0.495403964 | 0.210976871 | 0.83290532 | 0.984663086 |
| 0.308143473 | 0.210968955 | 0.832911497 | 0.984663086 |
| 0.272775076 | -0.210955351 | 0.832922112 | 0.984663086 |
| 3.227899532 | -0.210940646 | 0.832933586 | 0.984663086 |
| 0.517615091 | -0.210929362 | 0.832942392 | 0.984663086 |
| 2.189710442 | -0.210888791 | 0.832974051 | 0.984663086 |
| 0.411668016 | 0.210869291 | 0.832989268 | 0.984663086 |
| 0.124750293 | 0.210844269 | 0.833008793 | 0.984663086 |
| 2.081150749 | -0.210785844 | 0.833054385 | 0.984688351 |
| 2.666876123 | -0.210654984 | 0.833156504 | 0.984702003 |
| 1.207630303 | -0.21058392 | 0.833211961 | 0.984702003 |
| 1.546988466 | 0.210557545 | 0.833232543 | 0.984702003 |
| 0.18931522 | -0.210533577 | 0.833251249 | 0.984702003 |
| 0.112337159 | 0.210460583 | 0.833308213 | 0.984702003 |
| 0.280013908 | -0.210437151 | 0.833326499 | 0.984702003 |
| 2.794629581 | 0.210422661 | 0.833337808 | 0.984702003 |
| 2.126461061 | -0.210419685 | 0.83334013 | 0.984702003 |
| 2.70663364 | -0.210419128 | 0.833340565 | 0.984702003 |
| 1.151472972 | -0.210392429 | 0.833361401 | 0.984702003 |
| 0.421739583 | 0.210372606 | 0.833376871 | 0.984702003 |
| 0.394753928 | 0.210286138 | 0.833444354 | 0.984702003 |
| 0.113763722 | -0.210263421 | 0.833462083 | 0.984702003 |
| 3.236743153 | 0.210208758 | 0.833504744 | 0.984702003 |
| 0.175892179 | -0.210207304 | 0.833505879 | 0.984702003 |
| 1.115554613 | -0.210175929 | 0.833530366 | 0.984702003 |
| 0.361780215 | 0.210163128 | 0.833540357 | 0.984702003 |
| 2.692318385 | 0.210132883 | 0.833563962 | 0.984702003 |
| 2.868272048 | -0.210116795 | 0.833576517 | 0.984702003 |
| 0.444148735 | -0.2100862 | 0.833600396 | 0.984702003 |
| 1.274008548 | 0.210071506 | 0.833611864 | 0.984702003 |
| 3.226977583 | 0.210053797 | 0.833625685 | 0.984702003 |

| | | | |
|---|---|---|---|
| 0.273509449 | 0.209973376 | 0.833688452 | 0.984702003 |
| 0.136322931 | 0.209930483 | 0.833721931 | 0.984702003 |
| 0.508303495 | 0.209893457 | 0.833750829 | 0.984702003 |
| 2.662794349 | 0.209890736 | 0.833752952 | 0.984702003 |
| 0.707639782 | -0.209853728 | 0.833781837 | 0.984702003 |
| 2.095479137 | -0.209851257 | 0.833783767 | 0.984702003 |
| 1.512531637 | 0.209842263 | 0.833790786 | 0.984702003 |
| 0.117552913 | -0.209840055 | 0.833792509 | 0.984702003 |
| 1.030795086 | -0.209741634 | 0.833869329 | 0.984739147 |
| 1.181568061 | 0.209737698 | 0.833872401 | 0.984739147 |
| 0.860151637 | 0.209705778 | 0.833897316 | 0.984739967 |
| 1.369304729 | -0.209644608 | 0.833945061 | 0.984767747 |
| 1.716939252 | 0.20960572 | 0.833975415 | 0.984774989 |
| 0.243813441 | -0.209564252 | 0.834007783 | 0.984780629 |
| 0.423322081 | -0.20953754 | 0.834028633 | 0.984780629 |
| 0.622661868 | -0.209492991 | 0.834063406 | 0.984793087 |
| 0.822271725 | 0.209457851 | 0.834090835 | 0.984796875 |
| 0.619882866 | -0.209335519 | 0.834186326 | 0.984861893 |
| 1.517956787 | -0.209267786 | 0.834239198 | 0.984861893 |
| 3.228066185 | 0.209266634 | 0.834240097 | 0.984861893 |
| 1.673872527 | 0.209263177 | 0.834242796 | 0.984861893 |
| 2.722582807 | 0.209225673 | 0.834272072 | 0.984867858 |
| 0.504940136 | 0.209145147 | 0.834334932 | 0.984913468 |
| 0.727449835 | 0.209056144 | 0.83440441 | 0.984946711 |
| 1.079996778 | 0.209022197 | 0.83443091 | 0.984946711 |
| 0.289898644 | 0.209015975 | 0.834435768 | 0.984946711 |
| 1.59074286 | 0.208953606 | 0.834484456 | 0.984948089 |
| 0.139652682 | -0.208941677 | 0.834493769 | 0.984948089 |
| 3.23071073 | -0.208921383 | 0.834509611 | 0.984948089 |
| 1.058016947 | 0.208842074 | 0.834571525 | 0.984961364 |
| 0.68059925 | -0.208825577 | 0.834584404 | 0.984961364 |
| 0.262225797 | 0.208813881 | 0.834593535 | 0.984961364 |
| 3.233349267 | 0.208685202 | 0.834693993 | 0.985045702 |
| 0.348613157 | 0.208660275 | 0.834713453 | 0.985045702 |
| 0.210639615 | 0.208562267 | 0.834789969 | 0.985066836 |
| 0.132933354 | 0.208526013 | 0.834818274 | 0.985066836 |
| 2.692595981 | 0.208520152 | 0.83482285 | 0.985066836 |
| 0.24787605 | 0.208499391 | 0.834839058 | 0.985066836 |
| 0.606984094 | -0.208477473 | 0.83485617 | 0.985066836 |
| 2.665458375 | -0.208451139 | 0.83487673 | 0.985066836 |
| 0.350068791 | 0.208362253 | 0.834946127 | 0.985120129 |
| 0.340631644 | 0.20827222 | 0.835016421 | 0.98514753 |
| 0.171641309 | -0.208270258 | 0.835017953 | 0.98514753 |
| 0.25472529 | 0.208226016 | 0.835052496 | 0.98514753 |
| 1.847312874 | -0.208204461 | 0.835069325 | 0.98514753 |

| | | | |
|---|---|---|---|
| 2.67506628 | 0.208177339 | 0.835090502 | 0.98514753 |
| 0.320755065 | -0.208095237 | 0.835154606 | 0.98516887 |
| 2.676287311 | 0.208092103 | 0.835157053 | 0.98516887 |
| 1.197214673 | -0.208048335 | 0.835191227 | 0.985169902 |
| 0.233433523 | -0.208028917 | 0.835206389 | 0.985169902 |
| 0.191436531 | -0.207894265 | 0.835311527 | 0.985216593 |
| 1.10076883 | 0.207889931 | 0.835314911 | 0.985216593 |
| 0.280794103 | -0.20788512 | 0.835318668 | 0.985216593 |
| 0.259840044 | -0.207844386 | 0.835350474 | 0.985225527 |
| 3.234285354 | -0.207771225 | 0.835407602 | 0.985264323 |
| 2.694230799 | 0.207630483 | 0.835517501 | 0.985291054 |
| 1.07196676 | -0.207619844 | 0.835525808 | 0.985291054 |
| 1.563770419 | 0.207564841 | 0.835568759 | 0.985291054 |
| 0.473836442 | 0.207539685 | 0.835588403 | 0.985291054 |
| 0.46406907 | 0.207477068 | 0.8356373 | 0.985291054 |
| 2.101395301 | -0.207466669 | 0.835645421 | 0.985291054 |
| 2.101395301 | -0.207466669 | 0.835645421 | 0.985291054 |
| 2.101395301 | -0.207466669 | 0.835645421 | 0.985291054 |
| 0.502981129 | 0.207404236 | 0.835694175 | 0.985291054 |
| 0.097350844 | 0.207403213 | 0.835694973 | 0.985291054 |
| 0.647389863 | -0.207375282 | 0.835716785 | 0.985291054 |
| 0.705587205 | -0.207353644 | 0.835733683 | 0.985291054 |
| 0.290407099 | -0.207313521 | 0.835765015 | 0.985291054 |
| 0.351595786 | 0.207307729 | 0.835769538 | 0.985291054 |
| 3.234225278 | -0.20726376 | 0.835803875 | 0.985302965 |
| 0.682300631 | 0.207189127 | 0.835862159 | 0.985343104 |
| 3.231781146 | -0.207148246 | 0.835894084 | 0.98535217 |
| 0.436794352 | 0.207036899 | 0.835981041 | 0.985398275 |
| 1.57522244 | 0.207020943 | 0.835993502 | 0.985398275 |
| 0.334043946 | 0.207005062 | 0.836005905 | 0.985398275 |
| 1.113515599 | -0.206919669 | 0.836072595 | 0.985448314 |
| 0.102692696 | 0.20687294 | 0.83610909 | 0.98546276 |
| 0.33282852 | -0.206820933 | 0.836149707 | 0.985482065 |
| 1.657924261 | -0.206690414 | 0.836251644 | 0.985534847 |
| 2.653451827 | -0.206681291 | 0.83625877 | 0.985534847 |
| 0.416102478 | -0.206648783 | 0.836284159 | 0.985534847 |
| 3.231609813 | -0.206638544 | 0.836292156 | 0.985534847 |
| 2.668375946 | 0.206484422 | 0.836412532 | 0.985534847 |
| 1.704106642 | -0.206475054 | 0.836419849 | 0.985534847 |
| 1.559323017 | 0.206471107 | 0.836422931 | 0.985534847 |
| 0.356280162 | 0.206465702 | 0.836427153 | 0.985534847 |
| 0.287241078 | 0.20645882 | 0.836432529 | 0.985534847 |
| 1.172713463 | 0.206373311 | 0.836499317 | 0.985534847 |
| 2.545962865 | 0.20634111 | 0.836524468 | 0.985534847 |
| 0.484952815 | -0.206331935 | 0.836531635 | 0.985534847 |

| | | | |
| --- | --- | --- | --- |
| 2.070689301 | 0.206321911 | 0.836539464 | 0.985534847 |
| 2.685409411 | -0.206309333 | 0.836549289 | 0.985534847 |
| 0.35337586 | 0.206296923 | 0.836558982 | 0.985534847 |
| 2.682858659 | 0.206263246 | 0.836585286 | 0.985534847 |
| 1.121808376 | -0.206236005 | 0.836606565 | 0.985534847 |
| 0.550531115 | 0.206178096 | 0.836651797 | 0.985550161 |
| 1.120663512 | 0.206157295 | 0.836668045 | 0.985550161 |
| 0.183769748 | -0.205997346 | 0.836792984 | 0.985611971 |
| 0.244581835 | -0.205972701 | 0.836812235 | 0.985611971 |
| 0.281663822 | -0.205925755 | 0.836848907 | 0.985611971 |
| 3.235194886 | -0.205893542 | 0.83687407 | 0.985611971 |
| 0.07351675 | -0.205873014 | 0.836890106 | 0.985611971 |
| 3.232207722 | 0.205859444 | 0.836900706 | 0.985611971 |
| 3.234294121 | 0.205849742 | 0.836908284 | 0.985611971 |
| 0.104081174 | -0.20578779 | 0.836956679 | 0.985611971 |
| 0.233548164 | -0.20577459 | 0.836966991 | 0.985611971 |
| 0.175328755 | 0.205749865 | 0.836986305 | 0.985611971 |
| 1.671242793 | 0.205748753 | 0.836987174 | 0.985611971 |
| 1.640075178 | -0.205689063 | 0.837033802 | 0.985612408 |
| 2.647368888 | -0.205682443 | 0.837038974 | 0.985612408 |
| 1.294061878 | -0.205650447 | 0.837063968 | 0.985612408 |
| 0.202634659 | 0.205602433 | 0.837101477 | 0.985612408 |
| 0.209077986 | -0.205531271 | 0.837157069 | 0.985612408 |
| 2.651227731 | -0.205519555 | 0.837166221 | 0.985612408 |
| 1.211191811 | -0.205508497 | 0.83717486 | 0.985612408 |
| 2.707463388 | -0.205424123 | 0.837240775 | 0.985612408 |
| 1.143001075 | 0.205343024 | 0.837304132 | 0.985612408 |
| 2.651390023 | 0.205284356 | 0.837349966 | 0.985612408 |
| 0.364659134 | -0.205280668 | 0.837352847 | 0.985612408 |
| 0.136081288 | 0.205241913 | 0.837383125 | 0.985612408 |
| 1.208188212 | -0.205198674 | 0.837416906 | 0.985612408 |
| 1.268800595 | 0.205182975 | 0.83742917 | 0.985612408 |
| 2.089972423 | 0.205180605 | 0.837431022 | 0.985612408 |
| 0.335808959 | 0.205149394 | 0.837455407 | 0.985612408 |
| 0.660842657 | -0.205105217 | 0.837489921 | 0.985612408 |
| 0.634791349 | -0.205104494 | 0.837490485 | 0.985612408 |
| 0.191139764 | -0.205087962 | 0.837503402 | 0.985612408 |
| 1.155907864 | -0.205069582 | 0.837517762 | 0.985612408 |
| 3.23369977 | -0.205055818 | 0.837528515 | 0.985612408 |
| 2.670169994 | 0.205037344 | 0.837542948 | 0.985612408 |
| 0.610229508 | 0.204935848 | 0.837622247 | 0.985612408 |
| 0.081597728 | 0.204831935 | 0.837703436 | 0.985612408 |
| 0.336803197 | -0.204811048 | 0.837719755 | 0.985612408 |
| 0.257722586 | 0.204783188 | 0.837741522 | 0.985612408 |
| 0.274635609 | -0.204765798 | 0.83775511 | 0.985612408 |

| | | | |
|---|---|---|---|
| 3.24182255 | 0.204743521 | 0.837772516 | 0.985612408 |
| 0.104187179 | -0.20472934 | 0.837783596 | 0.985612408 |
| 3.226254894 | -0.204697279 | 0.837808647 | 0.985612408 |
| 2.693956985 | 0.204671147 | 0.837829064 | 0.985612408 |
| 0.486967367 | -0.204652597 | 0.837843558 | 0.985612408 |
| 2.690403685 | -0.204557525 | 0.837917844 | 0.985612408 |
| 2.759469602 | 0.204552779 | 0.837921552 | 0.985612408 |
| 1.652362814 | -0.204526044 | 0.837942442 | 0.985612408 |
| 0.292039083 | -0.204454283 | 0.837998514 | 0.985612408 |
| 0.404204636 | -0.204446884 | 0.838004296 | 0.985612408 |
| 0.769761172 | -0.204365327 | 0.838068024 | 0.985612408 |
| 0.220582504 | 0.204347694 | 0.838081802 | 0.985612408 |
| 0.34832734 | -0.204272907 | 0.83814024 | 0.985612408 |
| 0.140880877 | 0.204270354 | 0.838142236 | 0.985612408 |
| 0.261045534 | 0.204221345 | 0.838180532 | 0.985612408 |
| 0.525014098 | -0.204181709 | 0.838211504 | 0.985612408 |
| 1.624813141 | -0.204111648 | 0.838266252 | 0.985612408 |
| 0.659166698 | 0.204082568 | 0.838288977 | 0.985612408 |
| 0.535098325 | 0.204002516 | 0.838351533 | 0.985612408 |
| 3.231763001 | -0.203989478 | 0.838361721 | 0.985612408 |
| 0.435973605 | 0.203971706 | 0.838375609 | 0.985612408 |
| 2.672202808 | 0.203951526 | 0.83839138 | 0.985612408 |
| 2.671541943 | 0.203918111 | 0.838417492 | 0.985612408 |
| 1.589603907 | -0.203914558 | 0.838420268 | 0.985612408 |
| 0.458215318 | -0.203895566 | 0.83843511 | 0.985612408 |
| 0.479435513 | 0.203759705 | 0.838541283 | 0.985612408 |
| 0.445836808 | -0.203757027 | 0.838543376 | 0.985612408 |
| 0.302434508 | -0.203674303 | 0.838608025 | 0.985612408 |
| 0.657953883 | -0.203673803 | 0.838608415 | 0.985612408 |
| 1.379791722 | 0.203661562 | 0.838617981 | 0.985612408 |
| 0.47411344 | -0.203576858 | 0.838684179 | 0.985612408 |
| 3.230291094 | 0.203570879 | 0.838688852 | 0.985612408 |
| 0.075508106 | -0.203527176 | 0.838723007 | 0.985612408 |
| 0.31739999 | -0.20345196 | 0.838781791 | 0.985612408 |
| 0.254587995 | -0.203422616 | 0.838804725 | 0.985612408 |
| 0.403565945 | 0.203401167 | 0.838821488 | 0.985612408 |
| 0.81316879 | -0.203354597 | 0.838857885 | 0.985612408 |
| 0.473270302 | -0.203338346 | 0.838870586 | 0.985612408 |
| 0.618028124 | -0.203277391 | 0.838918226 | 0.985612408 |
| 0.186105347 | 0.203260837 | 0.838931164 | 0.985612408 |
| 0.346604381 | -0.203258202 | 0.838933224 | 0.985612408 |
| 2.132246292 | -0.20325389 | 0.838936594 | 0.985612408 |
| 2.194690467 | -0.203242369 | 0.838945599 | 0.985612408 |
| 2.079464633 | -0.203225306 | 0.838958934 | 0.985612408 |
| 2.114937701 | -0.203206251 | 0.838973827 | 0.985612408 |

| | | | |
|---|---|---|---|
| 0.147493392 | 0.20315112 | 0.839016917 | 0.985612408 |
| 3.229634928 | 0.203136975 | 0.839027972 | 0.985612408 |
| 1.134489318 | -0.20313042 | 0.839033095 | 0.985612408 |
| 1.22817085 | 0.20304362 | 0.839100939 | 0.985612408 |
| 0.464427427 | -0.203000254 | 0.839134834 | 0.985612408 |
| 0.688595916 | 0.20299077 | 0.839142246 | 0.985612408 |
| 0.632599142 | -0.202914465 | 0.839201888 | 0.985612408 |
| 0.154835187 | -0.202911435 | 0.839204256 | 0.985612408 |
| 3.238881085 | 0.202875537 | 0.839232315 | 0.985612408 |
| 0.187189945 | -0.202827493 | 0.839269868 | 0.985612408 |
| 0.48625695 | 0.202826185 | 0.839270891 | 0.985612408 |
| 2.83242078 | -0.202799094 | 0.839292066 | 0.985612408 |
| 0.34711552 | -0.20279551 | 0.839294868 | 0.985612408 |
| 0.519165446 | 0.202792458 | 0.839297253 | 0.985612408 |
| 3.239598631 | -0.20278317 | 0.839304513 | 0.985612408 |
| 0.632038388 | 0.202752258 | 0.839328676 | 0.985612408 |
| 0.182003421 | -0.202701703 | 0.839368192 | 0.985612408 |
| 0.104772871 | -0.202674511 | 0.839389447 | 0.985612408 |
| 2.761719128 | -0.202652762 | 0.839406447 | 0.985612408 |
| 0.457055025 | -0.202570266 | 0.839470932 | 0.985612408 |
| 0.735395259 | 0.202535229 | 0.839498321 | 0.985612408 |
| 0.328121787 | -0.202531507 | 0.83950123 | 0.985612408 |
| 0.201523803 | 0.202459071 | 0.839557852 | 0.985612408 |
| 0.223035475 | -0.202451047 | 0.839564125 | 0.985612408 |
| 3.234065628 | -0.202437913 | 0.839574392 | 0.985612408 |
| 2.713492877 | -0.20243673 | 0.839575316 | 0.985612408 |
| 0.746912148 | -0.20237896 | 0.839620475 | 0.985612408 |
| 0.418798397 | -0.20232719 | 0.839660945 | 0.985612408 |
| 0.5942659 | -0.202325496 | 0.839662269 | 0.985612408 |
| 0.78542356 | 0.20232549 | 0.839662274 | 0.985612408 |
| 1.574046705 | -0.202285066 | 0.839693874 | 0.985612408 |
| 3.236678313 | -0.202226588 | 0.839739589 | 0.985612408 |
| 2.148221889 | 0.202174495 | 0.839780311 | 0.985612408 |
| 3.233578201 | -0.202097578 | 0.839840441 | 0.985612408 |
| 2.691868247 | 0.202084151 | 0.839850938 | 0.985612408 |
| 0.222294393 | 0.20205999 | 0.839869826 | 0.985612408 |
| 0.726499033 | 0.202003103 | 0.839914299 | 0.985612408 |
| 2.73144616 | 0.20194918 | 0.839956454 | 0.985612408 |
| 0.454213127 | 0.20192945 | 0.839971878 | 0.985612408 |
| 1.086234431 | 0.201889381 | 0.840003204 | 0.985612408 |
| 2.043467599 | 0.201834589 | 0.84004604 | 0.985612408 |
| 0.225046603 | -0.201799727 | 0.840073295 | 0.985612408 |
| 2.04810994 | 0.201738668 | 0.840121032 | 0.985612408 |
| 0.222789625 | -0.201737031 | 0.840122311 | 0.985612408 |
| 0.516428551 | -0.201704528 | 0.840147723 | 0.985612408 |

| | | | |
|---|---|---|---|
| 1.18259456 | 0.2016968 | 0.840153764 | 0.985612408 |
| 1.258762091 | 0.201669953 | 0.840174754 | 0.985612408 |
| 0.824263601 | -0.201659833 | 0.840182666 | 0.985612408 |
| 2.159304805 | 0.201654545 | 0.8401868 | 0.985612408 |
| 1.170642098 | -0.20162414 | 0.840210572 | 0.985612408 |
| 0.375785499 | 0.201617935 | 0.840215423 | 0.985612408 |
| 1.18505544 | -0.20160142 | 0.840228335 | 0.985612408 |
| 0.824857936 | -0.201557022 | 0.840263047 | 0.985612408 |
| 1.132206077 | 0.201555396 | 0.840264318 | 0.985612408 |
| 0.507673347 | -0.20155361 | 0.840265714 | 0.985612408 |
| 0.404524475 | 0.201539649 | 0.84027663 | 0.985612408 |
| 3.236928597 | -0.201454011 | 0.840343586 | 0.985612408 |
| 3.242183589 | -0.201425236 | 0.840366084 | 0.985612408 |
| 1.623814319 | -0.201421027 | 0.840369375 | 0.985612408 |
| 0.634840568 | 0.201379747 | 0.840401651 | 0.985612408 |
| 1.571065932 | -0.201378639 | 0.840402517 | 0.985612408 |
| 2.089642344 | -0.20134349 | 0.840429999 | 0.985612408 |
| 0.294983158 | -0.201330441 | 0.840440201 | 0.985612408 |
| 3.242186297 | -0.201242866 | 0.840508675 | 0.985612408 |
| 0.690875557 | -0.201231629 | 0.840517461 | 0.985612408 |
| 3.235413494 | 0.201205219 | 0.840538111 | 0.985612408 |
| 1.129514477 | -0.201041892 | 0.840665818 | 0.985612408 |
| 0.132146283 | 0.201037275 | 0.840669428 | 0.985612408 |
| 2.136712266 | 0.201022059 | 0.840681326 | 0.985612408 |
| 1.511593705 | 0.201005122 | 0.840694569 | 0.985612408 |
| 0.65206703 | -0.200970781 | 0.840721421 | 0.985612408 |
| 1.606520588 | 0.200951151 | 0.840736771 | 0.985612408 |
| 0.231656558 | -0.200945965 | 0.840740826 | 0.985612408 |
| 0.28864213 | -0.200891772 | 0.840783202 | 0.985612408 |
| 0.166782941 | -0.200863895 | 0.840805 | 0.985612408 |
| 0.289090051 | -0.200859292 | 0.840808599 | 0.985612408 |
| 0.398375437 | 0.200842474 | 0.84082175 | 0.985612408 |
| 0.270050944 | -0.200823765 | 0.84083638 | 0.985612408 |
| 0.234341446 | 0.200814825 | 0.84084337 | 0.985612408 |
| 3.241361238 | 0.200799295 | 0.840855514 | 0.985612408 |
| 0.250131295 | -0.200782049 | 0.840869 | 0.985612408 |
| 0.278054621 | -0.200696477 | 0.840935915 | 0.985612408 |
| 0.275406831 | 0.200649829 | 0.840972393 | 0.985612408 |
| 0.494186784 | 0.200575398 | 0.841030597 | 0.985612408 |
| 0.167807207 | 0.200508232 | 0.841083121 | 0.985612408 |
| 0.130196417 | -0.200475124 | 0.841109011 | 0.985612408 |
| 2.110300356 | -0.200457538 | 0.841122763 | 0.985612408 |
| 2.721759212 | -0.200420036 | 0.841152091 | 0.985612408 |
| 1.127890724 | -0.200385129 | 0.841179389 | 0.985612408 |
| 0.327209151 | -0.200373018 | 0.84118886 | 0.985612408 |

| | | | |
|---|---|---|---|
| 1.270559138 | 0.200369476 | 0.84119163 | 0.985612408 |
| 1.575388032 | -0.200347984 | 0.841208437 | 0.985612408 |
| 2.094010871 | 0.200332228 | 0.841220759 | 0.985612408 |
| 0.131486904 | 0.200289741 | 0.841253986 | 0.985612408 |
| 0.195332634 | -0.200285057 | 0.841257649 | 0.985612408 |
| 2.697006704 | -0.200138836 | 0.841372001 | 0.985612408 |
| 3.231155144 | 0.20013115 | 0.841378012 | 0.985612408 |
| 2.694494476 | -0.200123399 | 0.841384074 | 0.985612408 |
| 1.210542761 | -0.200086296 | 0.841413091 | 0.985612408 |
| 2.121251776 | -0.200065575 | 0.841429296 | 0.985612408 |
| 0.124970891 | -0.200061169 | 0.841432742 | 0.985612408 |
| 3.23013594 | -0.200037583 | 0.841451188 | 0.985612408 |
| 0.160191007 | 0.199966165 | 0.841507043 | 0.985612408 |
| 3.235171269 | 0.199925727 | 0.84153867 | 0.985612408 |
| 0.358941828 | -0.199901049 | 0.84155797 | 0.985612408 |
| 0.696590564 | -0.199893001 | 0.841564264 | 0.985612408 |
| 2.6757926 | 0.199872007 | 0.841580684 | 0.985612408 |
| 0.138126695 | -0.199838055 | 0.841607238 | 0.985612408 |
| 1.638794996 | 0.199836232 | 0.841608664 | 0.985612408 |
| 0.057210552 | -0.199830999 | 0.841612757 | 0.985612408 |
| 0.259443317 | -0.199810998 | 0.8416284 | 0.985612408 |
| 0.263704374 | -0.199790506 | 0.841644427 | 0.985612408 |
| 0.217101587 | -0.19976055 | 0.841667856 | 0.985612408 |
| 0.156068131 | -0.19973791 | 0.841685563 | 0.985612408 |
| 1.144366791 | 0.199690324 | 0.841722782 | 0.985612408 |
| 0.542334882 | -0.199608356 | 0.841786892 | 0.985612408 |
| 2.718018823 | 0.199608257 | 0.84178697 | 0.985612408 |
| 0.501142257 | -0.199549683 | 0.841832784 | 0.985612408 |
| 2.172864427 | -0.199538001 | 0.841841921 | 0.985612408 |
| 0.631273331 | -0.199531741 | 0.841846817 | 0.985612408 |
| 0.30543805 | 0.199499823 | 0.841871782 | 0.985612408 |
| 0.521750759 | 0.199484322 | 0.841883906 | 0.985612408 |
| 0.209410254 | 0.199471251 | 0.84189413 | 0.985612408 |
| 1.225682663 | 0.199413398 | 0.841939381 | 0.985612408 |
| 0.348925599 | -0.199405972 | 0.841945189 | 0.985612408 |
| 1.072789394 | 0.199405804 | 0.841945321 | 0.985612408 |
| 0.539196032 | 0.199396877 | 0.841952304 | 0.985612408 |
| 2.655181456 | -0.199391635 | 0.841956403 | 0.985612408 |
| 0.266695423 | -0.199379067 | 0.841966234 | 0.985612408 |
| 0.803535284 | -0.199316668 | 0.842015042 | 0.985612408 |
| 0.091648626 | 0.19926638 | 0.842054376 | 0.985612408 |
| 0.826579827 | 0.199266223 | 0.842054499 | 0.985612408 |
| 0.263513004 | 0.199251103 | 0.842066327 | 0.985612408 |
| 0.838731189 | -0.199195292 | 0.842109982 | 0.985612408 |
| 0.413899894 | -0.19918594 | 0.842117298 | 0.985612408 |

| | | | |
|---|---|---|---|
| 2.092416194 | -0.199142333 | 0.842151407 | 0.985612408 |
| 2.717168076 | -0.199139161 | 0.842153888 | 0.985612408 |
| 1.192209899 | 0.199075125 | 0.842203979 | 0.985612408 |
| 3.233588694 | 0.199048956 | 0.842224449 | 0.985612408 |
| 2.817276791 | -0.19903638 | 0.842234287 | 0.985612408 |
| 3.229542771 | 0.19903253 | 0.842237298 | 0.985612408 |
| 3.229542771 | 0.19903253 | 0.842237298 | 0.985612408 |
| 2.116742286 | 0.199018615 | 0.842248183 | 0.985612408 |
| 1.216428048 | 0.199010662 | 0.842254404 | 0.985612408 |
| 0.170588926 | -0.198903794 | 0.842338002 | 0.985612408 |
| 2.030139258 | 0.198885735 | 0.842352128 | 0.985612408 |
| 0.557692621 | -0.198853407 | 0.842377417 | 0.985612408 |
| 0.270398994 | -0.198845706 | 0.842383442 | 0.985612408 |
| 0.281423369 | 0.198820356 | 0.842403272 | 0.985612408 |
| 0.318967936 | -0.198731972 | 0.842472413 | 0.985612408 |
| 2.198106085 | -0.198675346 | 0.84251671 | 0.985612408 |
| 0.382483587 | -0.198632494 | 0.842550233 | 0.985612408 |
| 3.230265451 | -0.198607605 | 0.842569704 | 0.985612408 |
| 0.216525045 | -0.198568666 | 0.842600166 | 0.985612408 |
| 0.664664551 | -0.198518472 | 0.842639434 | 0.985612408 |
| 0.142720916 | 0.198346133 | 0.84277426 | 0.985612408 |
| 0.188218504 | -0.1983081 | 0.842804014 | 0.985612408 |
| 1.17542452 | 0.198302787 | 0.842808171 | 0.985612408 |
| 0.736849043 | -0.198279497 | 0.842826392 | 0.985612408 |
| 1.564425958 | -0.198269386 | 0.842834302 | 0.985612408 |
| 2.808406188 | 0.198241996 | 0.842855731 | 0.985612408 |
| 0.174892968 | 0.198149187 | 0.842928342 | 0.985612408 |
| 0.773380266 | 0.198136748 | 0.842938074 | 0.985612408 |
| 0.323742306 | -0.198053928 | 0.843002871 | 0.985612408 |
| 0.205767675 | -0.198010755 | 0.843036649 | 0.985612408 |
| 0.092502422 | 0.197953063 | 0.843081787 | 0.985612408 |
| 0.516229854 | -0.197877802 | 0.843140672 | 0.985612408 |
| 0.262264503 | 0.197843785 | 0.843167288 | 0.985612408 |
| 3.232953601 | -0.197803847 | 0.843198536 | 0.985612408 |
| 3.229107526 | -0.197773998 | 0.843221891 | 0.985612408 |
| 0.077726958 | 0.1977733 | 0.843222437 | 0.985612408 |
| 0.072262681 | -0.197716859 | 0.843266599 | 0.985612408 |
| 0.181816977 | 0.197663645 | 0.843308235 | 0.985612408 |
| 0.126687782 | 0.197648688 | 0.843319939 | 0.985612408 |
| 0.257069312 | 0.197626746 | 0.843337108 | 0.985612408 |
| 0.299994368 | 0.197577454 | 0.843375676 | 0.985612408 |
| 0.390575969 | 0.197548682 | 0.843398189 | 0.985612408 |
| 0.145226119 | 0.197488283 | 0.84344545 | 0.985612408 |
| 0.593649313 | 0.19745543 | 0.843471157 | 0.985612408 |
| 0.59204437 | 0.197427469 | 0.843493035 | 0.985612408 |

| | | | |
|---|---|---|---|
| 0.248676859 | 0.197423243 | 0.843496342 | 0.985612408 |
| 0.154525471 | 0.197419332 | 0.843499403 | 0.985612408 |
| 0.345055347 | 0.197417264 | 0.843501021 | 0.985612408 |
| 2.100858687 | 0.197410308 | 0.843506464 | 0.985612408 |
| 0.672903874 | -0.197388528 | 0.843523506 | 0.985612408 |
| 0.120066881 | -0.197332515 | 0.843567337 | 0.985612408 |
| 3.231385889 | -0.197323169 | 0.84357465 | 0.985612408 |
| 1.577755776 | -0.197215369 | 0.843659004 | 0.985612408 |
| 0.607759408 | -0.197177263 | 0.843688823 | 0.985612408 |
| 1.639115038 | -0.197159272 | 0.843702902 | 0.985612408 |
| 0.54869136 | 0.197067423 | 0.843774776 | 0.985612408 |
| 0.326336649 | -0.197057996 | 0.843782153 | 0.985612408 |
| 1.276080412 | -0.197029699 | 0.843804297 | 0.985612408 |
| 0.191610375 | 0.196949042 | 0.843867415 | 0.985612408 |
| 2.095390172 | -0.196822654 | 0.843966323 | 0.985612408 |
| 2.078315511 | -0.19671344 | 0.844051792 | 0.985612408 |
| 2.101776464 | -0.196691337 | 0.84406909 | 0.985612408 |
| 0.423820526 | -0.196682129 | 0.844076296 | 0.985612408 |
| 0.416325677 | -0.196675312 | 0.844081631 | 0.985612408 |
| 1.650718206 | 0.196620964 | 0.844124164 | 0.985612408 |
| 1.599313284 | 0.196610751 | 0.844132157 | 0.985612408 |
| 3.231643607 | 0.196594505 | 0.844144871 | 0.985612408 |
| 0.305957612 | -0.196536611 | 0.84419018 | 0.985612408 |
| 0.414587353 | -0.196504588 | 0.844215242 | 0.985612408 |
| 1.127005651 | -0.196413187 | 0.844286775 | 0.985612408 |
| 0.104570095 | -0.19640832 | 0.844290585 | 0.985612408 |
| 1.042722701 | -0.196407869 | 0.844290938 | 0.985612408 |
| 1.672631432 | 0.196386467 | 0.844307688 | 0.985612408 |
| 0.343205783 | 0.196358253 | 0.84432977 | 0.985612408 |
| 0.196490868 | 0.196336617 | 0.844346703 | 0.985612408 |
| 0.13930076 | 0.19623871 | 0.844423331 | 0.985612408 |
| 0.423608802 | 0.196199648 | 0.844453903 | 0.985612408 |
| 0.946469838 | -0.196190838 | 0.844460799 | 0.985612408 |
| 2.12754101 | -0.196170056 | 0.844477064 | 0.985612408 |
| 0.12142983 | 0.196167567 | 0.844479013 | 0.985612408 |
| 0.097553261 | -0.196138659 | 0.844501638 | 0.985612408 |
| 2.711637884 | 0.196103961 | 0.844528796 | 0.985612408 |
| 1.061886011 | -0.196047572 | 0.844572932 | 0.985612408 |
| 0.288482098 | -0.196036861 | 0.844581315 | 0.985612408 |
| 3.23344663 | -0.196026827 | 0.844589168 | 0.985612408 |
| 1.619404694 | 0.196010868 | 0.844601659 | 0.985612408 |
| 1.250715846 | 0.196005763 | 0.844605656 | 0.985612408 |
| 0.242358518 | -0.196005342 | 0.844605985 | 0.985612408 |
| 0.820511733 | -0.196002469 | 0.844608233 | 0.985612408 |
| 0.715428682 | 0.195937323 | 0.844659224 | 0.985612408 |

| | | | |
|---|---|---|---|
| 0.309939122 | -0.195902815 | 0.844686234 | 0.985612408 |
| 0.25911124 | 0.195898426 | 0.84468967 | 0.985612408 |
| 2.848403086 | -0.195893719 | 0.844693354 | 0.985612408 |
| 0.455497604 | 0.195872377 | 0.844710058 | 0.985612408 |
| 1.409057264 | -0.19584127 | 0.844734407 | 0.985612408 |
| 0.184795878 | -0.195736893 | 0.844816106 | 0.985612408 |
| 3.227188687 | -0.195727264 | 0.844823644 | 0.985612408 |
| 2.114927823 | 0.195705274 | 0.844840856 | 0.985612408 |
| 0.390705166 | -0.195695155 | 0.844848776 | 0.985612408 |
| 2.704747554 | -0.195651752 | 0.844882751 | 0.985612408 |
| 1.15218886 | 0.195626369 | 0.84490262 | 0.985612408 |
| 2.65048842 | 0.195603643 | 0.844920409 | 0.985612408 |
| 1.11389277 | -0.195589324 | 0.844931617 | 0.985612408 |
| 0.158133872 | -0.195580319 | 0.844938666 | 0.985612408 |
| 0.533230227 | -0.195564965 | 0.844950684 | 0.985612408 |
| 3.231955519 | -0.195554795 | 0.844958646 | 0.985612408 |
| 3.231315795 | -0.195532758 | 0.844975895 | 0.985612408 |
| 0.527604547 | -0.195488596 | 0.845010465 | 0.985612408 |
| 0.691146609 | -0.195447504 | 0.84504263 | 0.985612408 |
| 2.127801145 | -0.195425771 | 0.845059643 | 0.985612408 |
| 1.782497603 | 0.195378184 | 0.845096894 | 0.985612408 |
| 1.120460867 | 0.195334238 | 0.845131295 | 0.985612408 |
| 1.285649991 | -0.195292326 | 0.845164105 | 0.985612408 |
| 2.13433332 | 0.195230553 | 0.845212461 | 0.985612408 |
| 1.12415827 | 0.195229163 | 0.84521355 | 0.985612408 |
| 1.191104766 | -0.195177607 | 0.845253909 | 0.985612408 |
| 3.22870071 | 0.195012228 | 0.845383375 | 0.985612408 |
| 1.698425779 | -0.194996711 | 0.845395522 | 0.985612408 |
| 0.088723533 | -0.194958697 | 0.845425282 | 0.985612408 |
| 0.182583051 | 0.194911476 | 0.84546225 | 0.985612408 |
| 1.695508058 | -0.194905208 | 0.845467157 | 0.985612408 |
| 1.695508058 | -0.194905208 | 0.845467157 | 0.985612408 |
| 0.484183466 | -0.194859747 | 0.845502747 | 0.985612408 |
| 1.339610976 | -0.194832089 | 0.8455244 | 0.985612408 |
| 1.339610976 | -0.194832089 | 0.8455244 | 0.985612408 |
| 1.339610976 | -0.194832089 | 0.8455244 | 0.985612408 |
| 1.339610976 | -0.194832089 | 0.8455244 | 0.985612408 |
| 0.223958691 | -0.194825688 | 0.845529412 | 0.985612408 |
| 0.154148342 | 0.194798238 | 0.845550902 | 0.985612408 |
| 2.172107635 | -0.194789994 | 0.845557356 | 0.985612408 |
| 0.390532034 | 0.194737435 | 0.845598504 | 0.985612408 |
| 0.480102036 | -0.194733493 | 0.84560159 | 0.985612408 |
| 0.147556651 | 0.194701689 | 0.845626489 | 0.985612408 |
| 2.653502747 | -0.194669996 | 0.845651303 | 0.985612408 |
| 0.405892451 | 0.194668751 | 0.845652277 | 0.985612408 |

| | | | |
|---|---|---|---|
| 0.489205799 | -0.19466626 | 0.845654227 | 0.985612408 |
| 0.239541772 | 0.194608815 | 0.845699202 | 0.985612408 |
| 0.2710504 | -0.19458686 | 0.845716391 | 0.985612408 |
| 1.561574102 | 0.194552022 | 0.845743666 | 0.985612408 |
| 2.768364507 | -0.194536149 | 0.845756093 | 0.985612408 |
| 0.289852907 | 0.194507703 | 0.845778365 | 0.985612408 |
| 0.800438387 | -0.1944916 | 0.845790973 | 0.985612408 |
| 0.113783362 | 0.194443132 | 0.84582892 | 0.985612408 |
| 0.216675731 | -0.194383915 | 0.845875284 | 0.985612408 |
| 0.098194615 | -0.19437537 | 0.845881974 | 0.985612408 |
| 3.230667801 | -0.194316634 | 0.845927961 | 0.985612408 |
| 0.535773082 | 0.194259246 | 0.845972894 | 0.985612408 |
| 0.248686307 | 0.194255004 | 0.845976216 | 0.985612408 |
| 0.133620941 | -0.194249278 | 0.845980699 | 0.985612408 |
| 0.392375503 | -0.194165751 | 0.846046099 | 0.985612408 |
| 0.309170512 | 0.194139623 | 0.846066557 | 0.985612408 |
| 1.592919127 | 0.19403106 | 0.846151562 | 0.985612408 |
| 0.176527175 | -0.194020807 | 0.84615959 | 0.985612408 |
| 0.267425146 | -0.193954056 | 0.846211857 | 0.985612408 |
| 1.172987705 | -0.193907429 | 0.846248367 | 0.985612408 |
| 3.235712766 | -0.193880309 | 0.846269602 | 0.985612408 |
| 1.573112562 | 0.193843437 | 0.846298474 | 0.985612408 |
| 0.868972887 | 0.193843326 | 0.846298561 | 0.985612408 |
| 0.300744321 | -0.193760554 | 0.846363375 | 0.985612408 |
| 0.404509254 | -0.193734478 | 0.846383794 | 0.985612408 |
| 0.675971561 | -0.193678077 | 0.846427959 | 0.985612408 |
| 0.168973792 | 0.193676528 | 0.846429171 | 0.985612408 |
| 0.254841918 | 0.193557657 | 0.846522256 | 0.985612408 |
| 0.944529205 | 0.193524992 | 0.846547835 | 0.985612408 |
| 0.312354506 | -0.193492337 | 0.846573407 | 0.985612408 |
| 0.088418734 | -0.19345702 | 0.846601064 | 0.985612408 |
| 2.729629572 | -0.19345343 | 0.846603875 | 0.985612408 |
| 0.35119325 | 0.193435478 | 0.846617933 | 0.985612408 |
| 0.730168347 | -0.193408263 | 0.846639245 | 0.985612408 |
| 0.284340922 | -0.193361973 | 0.846675495 | 0.985612408 |
| 0.311437041 | 0.193283947 | 0.846736598 | 0.985612408 |
| 0.43808626 | 0.19324756 | 0.846765093 | 0.985612408 |
| 2.153767322 | -0.193217388 | 0.846788721 | 0.985612408 |
| 1.201885653 | 0.19317488 | 0.846822011 | 0.985612408 |
| 0.055492093 | 0.19316754 | 0.846827759 | 0.985612408 |
| 3.230427983 | -0.193141954 | 0.846847797 | 0.985612408 |
| 0.26635931 | 0.193126503 | 0.846859897 | 0.985612408 |
| 0.268056483 | -0.19311479 | 0.84686907 | 0.985612408 |
| 2.701013126 | 0.193103127 | 0.846878204 | 0.985612408 |
| 2.701013126 | 0.193103127 | 0.846878204 | 0.985612408 |

| | | | |
| --- | --- | --- | --- |
| 1.085630307 | 0.193099747 | 0.846880851 | 0.985612408 |
| 3.232784273 | -0.193078029 | 0.84689786 | 0.985612408 |
| 1.149223558 | 0.193059415 | 0.846912436 | 0.985612408 |
| 0.203991566 | -0.192930325 | 0.847013535 | 0.985612408 |
| 3.237646737 | 0.192834952 | 0.847088229 | 0.985612408 |
| 0.122365462 | 0.192832925 | 0.847089817 | 0.985612408 |
| 0.460421431 | 0.192811696 | 0.847106443 | 0.985612408 |
| 1.191184483 | -0.192804084 | 0.847112405 | 0.985612408 |
| 0.443682103 | 0.192775937 | 0.847134449 | 0.985612408 |
| 2.155009241 | 0.192772505 | 0.847137138 | 0.985612408 |
| 1.208562432 | -0.192771013 | 0.847138306 | 0.985612408 |
| 2.163906284 | -0.192734878 | 0.847166607 | 0.985612408 |
| 2.685151338 | -0.192730613 | 0.847169947 | 0.985612408 |
| 0.834340527 | -0.192718316 | 0.847179578 | 0.985612408 |
| 0.24959496 | -0.192704166 | 0.84719066 | 0.985612408 |
| 1.230021901 | -0.192700619 | 0.847193438 | 0.985612408 |
| 2.682744874 | -0.192638215 | 0.847242314 | 0.985612408 |
| 1.64328688 | -0.192626302 | 0.847251645 | 0.985612408 |
| 0.309066717 | 0.192611269 | 0.847263419 | 0.985612408 |
| 0.641444278 | -0.192544171 | 0.847315972 | 0.985612408 |
| 1.158833998 | 0.192421671 | 0.847411919 | 0.985612408 |
| 3.235199975 | -0.192417415 | 0.847415252 | 0.985612408 |
| 1.192095269 | -0.192409958 | 0.847421093 | 0.985612408 |
| 0.341485944 | -0.192376266 | 0.847447482 | 0.985612408 |
| 1.213170296 | 0.192371573 | 0.847451158 | 0.985612408 |
| 2.167757588 | -0.192354574 | 0.847464473 | 0.985612408 |
| 0.322884872 | -0.192309486 | 0.847499788 | 0.985612408 |
| 1.627157313 | 0.192260341 | 0.847538282 | 0.985612408 |
| 3.23162668 | -0.192217321 | 0.847571979 | 0.985612408 |
| 1.671073793 | 0.192172836 | 0.847606823 | 0.985612408 |
| 2.10797607 | 0.192126961 | 0.847642757 | 0.985612408 |
| 2.108266144 | -0.192121207 | 0.847647264 | 0.985612408 |
| 0.419809474 | -0.192117829 | 0.84764991 | 0.985612408 |
| 0.216515258 | 0.192104081 | 0.847660678 | 0.985612408 |
| 0.369731714 | 0.192094967 | 0.847667817 | 0.985612408 |
| 0.291015386 | -0.192081599 | 0.847678288 | 0.985612408 |
| 0.075289164 | -0.192043621 | 0.847708037 | 0.985612408 |
| 3.232730845 | -0.191992172 | 0.847748337 | 0.985612408 |
| 0.335716936 | 0.191944466 | 0.847785706 | 0.985612408 |
| 3.232187521 | 0.191917683 | 0.847806686 | 0.985612408 |
| 0.415395011 | -0.19190371 | 0.847817631 | 0.985612408 |
| 0.79433123 | 0.191876053 | 0.847839296 | 0.985612408 |
| 2.878851504 | -0.191852542 | 0.847857713 | 0.985612408 |
| 0.989167403 | -0.191811286 | 0.84789003 | 0.985612408 |
| 1.594659503 | 0.191804581 | 0.847895282 | 0.985612408 |

| | | | |
|---|---|---|---|
| 0.535591727 | 0.191788348 | 0.847907999 | 0.985612408 |
| 1.071438771 | 0.191743729 | 0.84794295 | 0.985612408 |
| 0.645001083 | 0.19170069 | 0.847976665 | 0.985612408 |
| 0.732339175 | -0.191693003 | 0.847982687 | 0.985612408 |
| 1.19297867 | -0.191680239 | 0.847992686 | 0.985612408 |
| 1.162531547 | -0.191676066 | 0.847995955 | 0.985612408 |
| 1.229256033 | -0.191641046 | 0.848023389 | 0.985612408 |
| 0.512970186 | 0.191623529 | 0.848037111 | 0.985612408 |
| 2.651139338 | 0.191555322 | 0.848090542 | 0.985612408 |
| 0.375207099 | 0.191422307 | 0.848194745 | 0.985612408 |
| 0.328202269 | -0.191414525 | 0.848200841 | 0.985612408 |
| 1.709000175 | -0.191406114 | 0.848207431 | 0.985612408 |
| 0.707658256 | -0.191372285 | 0.848233932 | 0.985612408 |
| 0.423033845 | 0.191369736 | 0.848235929 | 0.985612408 |
| 2.0935476 | 0.191335235 | 0.848262957 | 0.985612408 |
| 0.145069391 | 0.191294385 | 0.84829496 | 0.985612408 |
| 0.737267712 | 0.191261172 | 0.848320979 | 0.985612408 |
| 0.566010537 | -0.191212697 | 0.848358957 | 0.985612408 |
| 0.679302052 | 0.191156582 | 0.848402919 | 0.985612408 |
| 2.711418835 | 0.191090902 | 0.848454375 | 0.985612408 |
| 0.514829315 | -0.191087259 | 0.848457229 | 0.985612408 |
| 0.47015102 | -0.191023275 | 0.848507358 | 0.985612408 |
| 0.523303177 | -0.190984804 | 0.848537499 | 0.985612408 |
| 0.580298148 | 0.190983194 | 0.84853876 | 0.985612408 |
| 0.170386262 | -0.190961744 | 0.848555565 | 0.985612408 |
| 3.240243457 | -0.190930916 | 0.848579718 | 0.985612408 |
| 2.112204892 | 0.190884155 | 0.848616355 | 0.985612408 |
| 0.438144827 | -0.190844349 | 0.848647542 | 0.985612408 |
| 0.222188219 | -0.190754908 | 0.848717618 | 0.985612408 |
| 2.09956288 | 0.190746635 | 0.8487241 | 0.985612408 |
| 2.188265056 | -0.190739043 | 0.848730048 | 0.985612408 |
| 0.443954727 | -0.190661248 | 0.848791001 | 0.985612408 |
| 0.375487198 | -0.190639953 | 0.848807687 | 0.985612408 |
| 2.698949293 | 0.19055064 | 0.848877665 | 0.985612408 |
| 0.276261574 | -0.190540086 | 0.848885935 | 0.985612408 |
| 2.056030556 | -0.19051988 | 0.848901767 | 0.985612408 |
| 2.694405208 | -0.190519287 | 0.848902231 | 0.985612408 |
| 0.285943593 | 0.190481187 | 0.848932084 | 0.985612408 |
| 3.237192259 | 0.190476774 | 0.848935542 | 0.985612408 |
| 0.118195855 | 0.190453537 | 0.848953749 | 0.985612408 |
| 2.703683935 | -0.190413749 | 0.848984924 | 0.985612408 |
| 0.145984919 | -0.190409432 | 0.848988307 | 0.985612408 |
| 0.549345062 | 0.190304159 | 0.849070795 | 0.985612408 |
| 0.108471 | -0.190293452 | 0.849079184 | 0.985612408 |
| 2.07576725 | -0.190275521 | 0.849093235 | 0.985612408 |

| | | | |
|---|---|---|---|
| 0.396659286 | 0.190271339 | 0.849096512 | 0.985612408 |
| 2.070275543 | 0.190237883 | 0.849122727 | 0.985612408 |
| 0.422873601 | -0.190230968 | 0.849128145 | 0.985612408 |
| 0.339303228 | 0.190177112 | 0.849170346 | 0.985612408 |
| 0.459599395 | 0.190171007 | 0.849175129 | 0.985612408 |
| 3.230182615 | 0.19016145 | 0.849182619 | 0.985612408 |
| 0.351056176 | -0.19004218 | 0.849276078 | 0.985612408 |
| 0.528998013 | 0.190039404 | 0.849278253 | 0.985612408 |
| 2.131893792 | 0.190032188 | 0.849283908 | 0.985612408 |
| 0.183775481 | -0.190016953 | 0.849295846 | 0.985612408 |
| 0.611137511 | -0.189972821 | 0.849330429 | 0.985612408 |
| 2.727818989 | 0.1899054 | 0.849383261 | 0.985612408 |
| 2.727818989 | 0.1899054 | 0.849383261 | 0.985612408 |
| 2.727818989 | 0.1899054 | 0.849383261 | 0.985612408 |
| 2.727818989 | 0.1899054 | 0.849383261 | 0.985612408 |
| 0.159559603 | -0.189880062 | 0.849403116 | 0.985612408 |
| 2.816579423 | 0.189847377 | 0.849428729 | 0.985612408 |
| 0.190360549 | -0.1898451 | 0.849430514 | 0.985612408 |
| 1.023694126 | -0.189760999 | 0.849496419 | 0.985612408 |
| 0.126471847 | 0.189715597 | 0.849531998 | 0.985612408 |
| 0.30567689 | -0.189647155 | 0.849585633 | 0.985612408 |
| 1.602187965 | 0.189561075 | 0.849653092 | 0.985612408 |
| 0.295144011 | 0.189554149 | 0.84965852 | 0.985612408 |
| 3.228745299 | -0.18949708 | 0.849703243 | 0.985612408 |
| 0.236500422 | 0.189496933 | 0.849703358 | 0.985612408 |
| 2.088757122 | -0.189496629 | 0.849703597 | 0.985612408 |
| 0.119241085 | 0.189385108 | 0.849790995 | 0.985612408 |
| 2.065639328 | 0.189383623 | 0.849792159 | 0.985612408 |
| 2.669000417 | 0.189370078 | 0.849802774 | 0.985612408 |
| 3.232007155 | -0.18935139 | 0.84981742 | 0.985612408 |
| 2.110600423 | -0.189337875 | 0.849828012 | 0.985612408 |
| 0.409960198 | -0.189335865 | 0.849829587 | 0.985612408 |
| 2.65701649 | -0.189301134 | 0.849856806 | 0.985612408 |
| 3.234041408 | -0.189285216 | 0.849869282 | 0.985612408 |
| 0.236322473 | 0.189284691 | 0.849869693 | 0.985612408 |
| 0.449077673 | -0.189282749 | 0.849871215 | 0.985612408 |
| 0.227955205 | 0.189218344 | 0.849921691 | 0.985612408 |
| 0.782410462 | 0.189162237 | 0.849965664 | 0.985612408 |
| 0.586550808 | 0.189141037 | 0.849982279 | 0.985612408 |
| 0.425971187 | -0.189104108 | 0.850011222 | 0.985612408 |
| 0.625003293 | -0.189023657 | 0.850074275 | 0.985612408 |
| 0.649710947 | -0.189008762 | 0.85008595 | 0.985612408 |
| 0.564140281 | -0.188980261 | 0.850108287 | 0.985612408 |
| 0.715997071 | 0.188974222 | 0.850113021 | 0.985612408 |
| 0.475643139 | 0.188946538 | 0.850134719 | 0.985612408 |

| | | | |
|---|---|---|---|
| 0.32704689 | 0.188911154 | 0.850162451 | 0.985612408 |
| 3.238866894 | 0.188909999 | 0.850163357 | 0.985612408 |
| 1.108014281 | 0.188786504 | 0.85026015 | 0.985612408 |
| 0.764639061 | -0.188758849 | 0.850281826 | 0.985612408 |
| 1.118193046 | -0.188750437 | 0.850288419 | 0.985612408 |
| 0.930811035 | 0.188741075 | 0.850295757 | 0.985612408 |
| 0.162313976 | 0.188656682 | 0.850361905 | 0.985612408 |
| 0.608637202 | -0.188560385 | 0.850437384 | 0.985612408 |
| 2.696929264 | -0.188530955 | 0.850460452 | 0.985612408 |
| 0.144662678 | -0.188523769 | 0.850466085 | 0.985612408 |
| 0.353820226 | 0.188522689 | 0.850466931 | 0.985612408 |
| 0.118119375 | 0.188522317 | 0.850467223 | 0.985612408 |
| 0.475554323 | 0.188514468 | 0.850473375 | 0.985612408 |
| 0.684096492 | -0.18849773 | 0.850486495 | 0.985612408 |
| 0.638117247 | 0.188467622 | 0.850510094 | 0.985612408 |
| 2.723364033 | 0.18842147 | 0.85054627 | 0.985612408 |
| 1.13495628 | -0.188390955 | 0.85057019 | 0.985612408 |
| 0.46663212 | -0.188380255 | 0.850578577 | 0.985612408 |
| 1.696215852 | 0.188368049 | 0.850588145 | 0.985612408 |
| 0.119913786 | 0.188347195 | 0.850604491 | 0.985612408 |
| 2.203490101 | -0.188288548 | 0.850650462 | 0.985612408 |
| 3.239544651 | 0.188283747 | 0.850654226 | 0.985612408 |
| 0.337627228 | -0.188217971 | 0.850705786 | 0.985612408 |
| 0.409587083 | -0.188217263 | 0.85070634 | 0.985612408 |
| 2.154028651 | -0.188200031 | 0.850719848 | 0.985612408 |
| 2.100639427 | 0.188199717 | 0.850720095 | 0.985612408 |
| 0.547537886 | -0.188188237 | 0.850729093 | 0.985612408 |
| 1.662660374 | -0.188130304 | 0.850774506 | 0.985612408 |
| 0.276478639 | -0.188025934 | 0.850856321 | 0.985612408 |
| 0.138994039 | -0.188021262 | 0.850859984 | 0.985612408 |
| 1.545477503 | 0.187997609 | 0.850878525 | 0.985612408 |
| 0.207066419 | -0.187956051 | 0.850911103 | 0.985612408 |
| 2.679691854 | -0.187894753 | 0.850959156 | 0.985612408 |
| 0.523390937 | 0.187814368 | 0.851022172 | 0.985612408 |
| 1.555969808 | -0.187810869 | 0.851024915 | 0.985612408 |
| 1.063575151 | 0.187809476 | 0.851026008 | 0.985612408 |
| 0.160934448 | -0.187745472 | 0.851076182 | 0.985612408 |
| 0.705170904 | 0.187725337 | 0.851091967 | 0.985612408 |
| 0.670786953 | 0.18770249 | 0.851109878 | 0.985612408 |
| 2.130082444 | 0.187696986 | 0.851114193 | 0.985612408 |
| 0.169338669 | 0.18758607 | 0.851201147 | 0.985612408 |
| 3.24071745 | 0.18757387 | 0.851210711 | 0.985612408 |
| 3.230145223 | -0.187539622 | 0.851237561 | 0.985612408 |
| 2.711100286 | -0.187515979 | 0.851256097 | 0.985612408 |
| 2.722857217 | 0.187463498 | 0.851297241 | 0.985612408 |

| | | | |
|---|---|---|---|
| 1.640898707 | 0.187446727 | 0.851310389 | 0.985612408 |
| 1.070994068 | -0.187427939 | 0.851325118 | 0.985612408 |
| 0.734763068 | 0.187425662 | 0.851326904 | 0.985612408 |
| 2.80809406 | -0.187398629 | 0.851348097 | 0.985612408 |
| 0.57375962 | -0.187396931 | 0.851349428 | 0.985612408 |
| 2.668075138 | 0.187354301 | 0.85138285 | 0.985612408 |
| 0.510205252 | -0.187350664 | 0.851385702 | 0.985612408 |
| 0.662034304 | 0.18732366 | 0.851406873 | 0.985612408 |
| 0.662133705 | 0.187321546 | 0.851408531 | 0.985612408 |
| 0.312400163 | -0.187313088 | 0.851415162 | 0.985612408 |
| 1.563394849 | -0.187281599 | 0.851439849 | 0.985612408 |
| 1.225657192 | 0.187267787 | 0.851450679 | 0.985612408 |
| 0.163585399 | -0.187262356 | 0.851454937 | 0.985612408 |
| 1.685976955 | 0.187245627 | 0.851468052 | 0.985612408 |
| 2.753271927 | 0.187237759 | 0.851474221 | 0.985612408 |
| 2.097000473 | -0.187229392 | 0.851480781 | 0.985612408 |
| 2.080143542 | -0.187226683 | 0.851482905 | 0.985612408 |
| 0.252065121 | 0.187161751 | 0.851533814 | 0.985612408 |
| 0.324246794 | -0.187099346 | 0.851582741 | 0.985612408 |
| 0.523405462 | -0.187062193 | 0.85161187 | 0.985612408 |
| 0.523405462 | -0.187062193 | 0.85161187 | 0.985612408 |
| 2.152104246 | -0.187052418 | 0.851619534 | 0.985612408 |
| 0.546688268 | -0.187046925 | 0.851623842 | 0.985612408 |
| 0.311431586 | -0.187032842 | 0.851634883 | 0.985612408 |
| 2.69376632 | -0.186929743 | 0.851715719 | 0.985612408 |
| 2.678919172 | 0.186915398 | 0.851726966 | 0.985612408 |
| 0.318491889 | 0.186890928 | 0.851746152 | 0.985612408 |
| 2.72453816 | -0.186876657 | 0.851757342 | 0.985612408 |
| 0.06603583 | -0.18687311 | 0.851760123 | 0.985612408 |
| 1.292881704 | -0.186841533 | 0.851784882 | 0.985612408 |
| 2.815444027 | -0.186837293 | 0.851788206 | 0.985612408 |
| 0.509555271 | 0.1868059 | 0.851812821 | 0.985612408 |
| 0.293489236 | 0.186801278 | 0.851816445 | 0.985612408 |
| 2.082489996 | -0.186789915 | 0.851825355 | 0.985612408 |
| 0.643221076 | -0.186762772 | 0.851846637 | 0.985612408 |
| 0.246456532 | -0.186745073 | 0.851860514 | 0.985612408 |
| 0.116422843 | -0.186736978 | 0.851866861 | 0.985612408 |
| 2.561066791 | -0.186725912 | 0.851875538 | 0.985612408 |
| 1.067158214 | 0.18671545 | 0.851883742 | 0.985612408 |
| 0.398873982 | 0.186682669 | 0.851909445 | 0.985612408 |
| 0.182429511 | -0.186664829 | 0.851923433 | 0.985612408 |
| 2.04136058 | -0.186663275 | 0.851924652 | 0.985612408 |
| 0.409218693 | -0.18662216 | 0.851956891 | 0.985612408 |
| 2.110833812 | 0.18661484 | 0.851962631 | 0.985612408 |
| 0.68655104 | -0.186545106 | 0.85201731 | 0.985612408 |

| | | | |
|---|---|---|---|
| 3.236096007 | 0.186404695 | 0.852127411 | 0.985612408 |
| 3.240604071 | 0.186387112 | 0.852141199 | 0.985612408 |
| 0.228524414 | 0.186376901 | 0.852149205 | 0.985612408 |
| 0.285617824 | 0.186316281 | 0.85219674 | 0.985612408 |
| 0.290596753 | -0.18626552 | 0.852236545 | 0.985612408 |
| 0.512110732 | -0.186256326 | 0.852243755 | 0.985612408 |
| 0.267775806 | -0.186223416 | 0.852269561 | 0.985612408 |
| 0.425675408 | 0.186212015 | 0.852278502 | 0.985612408 |
| 3.238350496 | -0.186202281 | 0.852286135 | 0.985612408 |
| 0.111254352 | -0.186195169 | 0.852291712 | 0.985612408 |
| 1.149062186 | -0.186188972 | 0.852296572 | 0.985612408 |
| 0.131268185 | -0.186184551 | 0.852300039 | 0.985612408 |
| 0.186612129 | 0.186141027 | 0.852334169 | 0.985612408 |
| 0.545248741 | -0.186125372 | 0.852346446 | 0.985612408 |
| 0.443637157 | 0.186090905 | 0.852373474 | 0.985612408 |
| 1.538068988 | 0.186032043 | 0.852419634 | 0.985612408 |
| 1.05709544 | 0.186015271 | 0.852432786 | 0.985612408 |
| 0.246265687 | -0.186014908 | 0.85243307 | 0.985612408 |
| 0.20199464 | -0.185998526 | 0.852445917 | 0.985612408 |
| 0.665094848 | 0.185985241 | 0.852456336 | 0.985612408 |
| 0.411115019 | 0.185929004 | 0.852500437 | 0.985612408 |
| 2.702922205 | -0.185915401 | 0.852511104 | 0.985612408 |
| 0.300621099 | -0.185908782 | 0.852516295 | 0.985612408 |
| 0.374285541 | 0.185901327 | 0.852522142 | 0.985612408 |
| 3.233832385 | -0.185872937 | 0.852544406 | 0.985612408 |
| 2.675065956 | 0.185860521 | 0.852554143 | 0.985612408 |
| 2.099807204 | 0.185844272 | 0.852566885 | 0.985612408 |
| 2.737766091 | 0.185842715 | 0.852568106 | 0.985612408 |
| 0.742822628 | 0.185797159 | 0.852603832 | 0.985612408 |
| 1.360042098 | -0.185781261 | 0.8526163 | 0.985612408 |
| 0.101735136 | 0.185748831 | 0.852641733 | 0.985612408 |
| 0.114433215 | -0.185746141 | 0.852643843 | 0.985612408 |
| 0.585179262 | -0.185742062 | 0.852647042 | 0.985612408 |
| 1.739322585 | 0.185741378 | 0.852647578 | 0.985612408 |
| 0.173580203 | 0.185646876 | 0.852721691 | 0.985644308 |
| 0.760902159 | -0.185597569 | 0.85276036 | 0.985644308 |
| 0.670793052 | -0.185584495 | 0.852770614 | 0.985644308 |
| 0.850440821 | 0.185582468 | 0.852772203 | 0.985644308 |
| 0.574960182 | 0.185506519 | 0.852831768 | 0.985644308 |
| 0.26795115 | -0.185468226 | 0.8528618 | 0.985644308 |
| 2.762645453 | -0.185464816 | 0.852864474 | 0.985644308 |
| 0.684984401 | 0.185458901 | 0.852869113 | 0.985644308 |
| 0.58518227 | 0.185396773 | 0.852917839 | 0.985672602 |
| 0.362610817 | -0.185337311 | 0.852964475 | 0.985690983 |
| 3.237583982 | -0.185314671 | 0.852982231 | 0.985690983 |

| | | | |
|---|---|---|---|
| 0.38072392 | 0.185215817 | 0.853059764 | 0.985752561 |
| 0.40248651 | -0.18503874 | 0.85319865 | 0.98580467 |
| 0.23502302 | 0.185032638 | 0.853203436 | 0.98580467 |
| 0.108162603 | 0.184997814 | 0.85323075 | 0.98580467 |
| 0.277717163 | -0.184976761 | 0.853247263 | 0.98580467 |
| 1.112121468 | -0.184931617 | 0.853282672 | 0.98580467 |
| 1.583732575 | 0.184900655 | 0.853306957 | 0.98580467 |
| 0.296766658 | 0.18488957 | 0.853315652 | 0.98580467 |
| 1.586520256 | 0.184863259 | 0.853336289 | 0.98580467 |
| 1.079504623 | -0.184853077 | 0.853344276 | 0.98580467 |
| 1.685829974 | -0.184849195 | 0.85334732 | 0.98580467 |
| 0.103974576 | -0.184713033 | 0.853454123 | 0.985887546 |
| 1.647871729 | -0.184685345 | 0.853475841 | 0.985887546 |
| 0.331080668 | 0.184638736 | 0.853512402 | 0.985887546 |
| 2.116979785 | -0.18454399 | 0.85358672 | 0.985887546 |
| 0.356818021 | -0.184515161 | 0.853609335 | 0.985887546 |
| 0.753721942 | 0.184505314 | 0.853617059 | 0.985887546 |
| 2.061498408 | 0.184502604 | 0.853619184 | 0.985887546 |
| 1.626625454 | -0.184486317 | 0.85363196 | 0.985887546 |
| 2.112971931 | 0.184387754 | 0.853709276 | 0.985887546 |
| 0.47358153 | -0.184359291 | 0.853731603 | 0.985887546 |
| 0.371980261 | -0.184350815 | 0.853738253 | 0.985887546 |
| 3.231658448 | 0.184340727 | 0.853746166 | 0.985887546 |
| 2.128599504 | -0.1843091 | 0.853770976 | 0.985887546 |
| 2.73223937 | -0.184290959 | 0.853785206 | 0.985887546 |
| 1.141025969 | -0.184265128 | 0.85380547 | 0.985887546 |
| 0.739606556 | 0.184263133 | 0.853807034 | 0.985887546 |
| 1.09042368 | -0.184177455 | 0.853874245 | 0.985931771 |
| 1.050966928 | 0.184140464 | 0.853903263 | 0.985931771 |
| 2.717693729 | -0.184121574 | 0.853918082 | 0.985931771 |
| 1.480353509 | -0.184041835 | 0.853980636 | 0.985975996 |
| 2.71109155 | -0.183928123 | 0.854069842 | 0.985990372 |
| 1.128194453 | 0.183894076 | 0.854096552 | 0.985990372 |
| 0.476879328 | -0.183847823 | 0.854132838 | 0.985990372 |
| 0.452953684 | -0.183807296 | 0.854164633 | 0.985990372 |
| 0.539443631 | -0.183705956 | 0.854244136 | 0.985990372 |
| 1.602118471 | -0.183684606 | 0.854260886 | 0.985990372 |
| 0.772553103 | 0.183682886 | 0.854262235 | 0.985990372 |
| 1.259791099 | -0.18364585 | 0.854291291 | 0.985990372 |
| 0.279551106 | -0.18360411 | 0.854324039 | 0.985990372 |
| 0.174358338 | -0.183581732 | 0.854341595 | 0.985990372 |
| 1.69115212 | 0.183552273 | 0.854364707 | 0.985990372 |
| 2.683785183 | -0.183535162 | 0.854378132 | 0.985990372 |
| 2.697603598 | 0.183521549 | 0.854388813 | 0.985990372 |
| 0.169731934 | 0.183520213 | 0.85438986 | 0.985990372 |

| | | | |
|---|---|---|---|
| 0.057858012 | 0.1835173 | 0.854392146 | 0.985990372 |
| 3.237477585 | 0.183501403 | 0.854404618 | 0.985990372 |
| 1.138714015 | -0.183500468 | 0.854405352 | 0.985990372 |
| 0.46549895 | -0.18338317 | 0.85449738 | 0.986049979 |
| 0.227091646 | 0.183292732 | 0.854568337 | 0.986049979 |
| 2.185250528 | 0.183285875 | 0.854573717 | 0.986049979 |
| 1.138684218 | 0.18327322 | 0.854583646 | 0.986049979 |
| 0.188279031 | -0.183266857 | 0.854588638 | 0.986049979 |
| 0.423611036 | 0.183158731 | 0.854673475 | 0.986049979 |
| 0.584370801 | -0.183154682 | 0.854676651 | 0.986049979 |
| 0.618164777 | 0.18311254 | 0.854709717 | 0.986049979 |
| 1.620483277 | -0.183107319 | 0.854713813 | 0.986049979 |
| 3.228062282 | 0.183097191 | 0.854721759 | 0.986049979 |
| 0.306943149 | 0.183084562 | 0.854731669 | 0.986049979 |
| 0.488911527 | 0.183063708 | 0.854748032 | 0.986049979 |
| 2.155601509 | -0.183013447 | 0.854787468 | 0.986067495 |
| 2.719380557 | 0.182962265 | 0.854827627 | 0.986085844 |
| 1.578052158 | -0.182912958 | 0.854866316 | 0.986098753 |
| 1.561324405 | -0.182865554 | 0.854903511 | 0.986098753 |
| 0.202778033 | -0.182813059 | 0.854944701 | 0.986098753 |
| 0.562073817 | 0.182798354 | 0.854956241 | 0.986098753 |
| 3.234315244 | -0.182793453 | 0.854960085 | 0.986098753 |
| 0.991107473 | -0.182691964 | 0.855039722 | 0.98613367 |
| 1.057247171 | 0.182677544 | 0.855051037 | 0.98613367 |
| 1.107223027 | 0.182635045 | 0.855084385 | 0.98613367 |
| 0.307011746 | 0.182582841 | 0.855125349 | 0.98613367 |
| 0.206686902 | 0.182535651 | 0.855162379 | 0.98613367 |
| 0.128313206 | 0.182490667 | 0.855197678 | 0.98613367 |
| 0.613895497 | 0.182480937 | 0.855205313 | 0.98613367 |
| 0.255098297 | 0.182460324 | 0.855221489 | 0.98613367 |
| 0.330895242 | 0.182441666 | 0.85523613 | 0.98613367 |
| 0.252622251 | -0.182421881 | 0.855251656 | 0.98613367 |
| 0.726421827 | -0.182404562 | 0.855265246 | 0.98613367 |
| 2.709271102 | -0.182351627 | 0.855306785 | 0.98613367 |
| 0.339833605 | -0.182350985 | 0.855307289 | 0.98613367 |
| 1.053420783 | -0.182313036 | 0.855337069 | 0.98613367 |
| 2.773570286 | -0.182291239 | 0.855354174 | 0.98613367 |
| 0.334506035 | -0.182224934 | 0.855406206 | 0.986165694 |
| 0.565537642 | 0.182149379 | 0.855465498 | 0.986206085 |
| 0.489622547 | -0.182077271 | 0.855522086 | 0.986243357 |
| 3.240363023 | -0.182000218 | 0.855582555 | 0.986265453 |
| 0.253031043 | -0.181987918 | 0.855592207 | 0.986265453 |
| 1.635156765 | -0.181959209 | 0.855614738 | 0.986265453 |
| 2.083371544 | -0.181923133 | 0.85564305 | 0.986265453 |
| 0.270860061 | -0.181898297 | 0.855662541 | 0.986265453 |

| | | | |
|---|---|---|---|
| 1.125812819 | -0.18185402 | 0.855697289 | 0.986277545 |
| 1.409973087 | 0.181693254 | 0.855823461 | 0.986395007 |
| 1.159494906 | -0.181636885 | 0.8558677 | 0.986418033 |
| 1.214500335 | 0.181547021 | 0.855938229 | 0.986420561 |
| 2.144367879 | -0.181533751 | 0.855948644 | 0.986420561 |
| 0.614923738 | -0.181512342 | 0.855965447 | 0.986420561 |
| 2.129555834 | 0.181467352 | 0.856000757 | 0.986420561 |
| 0.57188887 | -0.181454839 | 0.856010578 | 0.986420561 |
| 0.673820304 | -0.181448616 | 0.856015462 | 0.986420561 |
| 1.156841989 | -0.181329268 | 0.856109134 | 0.986500544 |
| 0.521500376 | 0.181258461 | 0.856164709 | 0.986530906 |
| 0.843177165 | -0.181233868 | 0.856184012 | 0.986530906 |
| 0.339197962 | 0.181113097 | 0.856278805 | 0.98661217 |
| 0.283736555 | 0.181055766 | 0.856323805 | 0.986636059 |
| 0.421577999 | 0.180999915 | 0.856367642 | 0.986658608 |
| 0.301376883 | 0.180915304 | 0.856434056 | 0.98667981 |
| 2.701584762 | -0.180891594 | 0.856452667 | 0.98667981 |
| 0.45258282 | -0.180883719 | 0.856458848 | 0.98667981 |
| 0.541093575 | -0.180778878 | 0.856541143 | 0.986721725 |
| 1.590034986 | -0.180743368 | 0.856569017 | 0.986721725 |
| 0.241361233 | 0.180740854 | 0.85657099 | 0.986721725 |
| 0.522094517 | -0.180713697 | 0.856592307 | 0.986721725 |
| 2.678829616 | -0.180655666 | 0.85663786 | 0.986741398 |
| 0.064442499 | 0.180630105 | 0.856657924 | 0.986741398 |
| 2.081128015 | -0.180524777 | 0.856740605 | 0.986792124 |
| 0.216825258 | 0.180492679 | 0.856765802 | 0.986792124 |
| 2.863503097 | 0.180461493 | 0.856790282 | 0.986792124 |
| 2.732433571 | -0.180428524 | 0.856816163 | 0.986792124 |
| 0.23858445 | 0.180409493 | 0.856831102 | 0.986792124 |
| 2.156584809 | 0.180388495 | 0.856847585 | 0.986792124 |
| 0.204123706 | -0.180333921 | 0.856890427 | 0.986805151 |
| 0.456004986 | 0.18028892 | 0.856925754 | 0.986805151 |
| 0.64521169 | -0.180281333 | 0.85693171 | 0.986805151 |
| 0.2868503 | 0.18020912 | 0.856988399 | 0.986818022 |
| 2.138040851 | 0.18020526 | 0.856991429 | 0.986818022 |
| 1.054580297 | 0.180161075 | 0.857026116 | 0.986830014 |
| 0.582135792 | 0.180095187 | 0.857077841 | 0.986842295 |
| 0.392968209 | -0.180085655 | 0.857085324 | 0.986842295 |
| 0.651844604 | 0.180014019 | 0.857141563 | 0.9868791 |
| 2.099033215 | 0.179957259 | 0.857186123 | 0.986890405 |
| 3.230675113 | -0.179939675 | 0.857199927 | 0.986890405 |
| 0.138753605 | -0.179860931 | 0.857261747 | 0.986914358 |
| 2.704378785 | -0.179851337 | 0.85726928 | 0.986914358 |
| 0.12861324 | 0.179778198 | 0.8573267 | 0.986952516 |
| 0.50003948 | 0.179658477 | 0.857420693 | 0.986971603 |

| | | | |
|---|---|---|---|
| 0.394832037 | -0.179623692 | 0.857448004 | 0.986971603 |
| 0.67113516 | 0.179612974 | 0.857456418 | 0.986971603 |
| 0.57776436 | 0.179603231 | 0.857464068 | 0.986971603 |
| 0.065034219 | -0.179602484 | 0.857464654 | 0.986971603 |
| 2.188340947 | 0.179502575 | 0.857543096 | 0.987006256 |
| 1.648484116 | -0.179502299 | 0.857543312 | 0.987006256 |
| 3.234192253 | 0.179322581 | 0.857684417 | 0.987057414 |
| 2.130555658 | 0.17927894 | 0.857718682 | 0.987057414 |
| 1.641737089 | -0.17926492 | 0.85772969 | 0.987057414 |
| 2.111206244 | -0.179205291 | 0.85777651 | 0.987057414 |
| 0.22669938 | -0.179200943 | 0.857779923 | 0.987057414 |
| 0.442806827 | -0.179187739 | 0.857790291 | 0.987057414 |
| 1.613816872 | 0.179174147 | 0.857800963 | 0.987057414 |
| 1.166471282 | 0.17915773 | 0.857813853 | 0.987057414 |
| 0.345208449 | -0.179144961 | 0.857823879 | 0.987057414 |
| 2.084766679 | 0.179124471 | 0.857839968 | 0.987057414 |
| 0.491770397 | 0.179105571 | 0.857854808 | 0.987057414 |
| 0.623697748 | -0.17906987 | 0.85788284 | 0.987061734 |
| 1.614869786 | -0.17899503 | 0.857941604 | 0.987065099 |
| 0.139076828 | -0.178957748 | 0.857970878 | 0.987065099 |
| 1.404950945 | 0.178891689 | 0.858022749 | 0.987065099 |
| 0.42379467 | -0.178884907 | 0.858028074 | 0.987065099 |
| 0.42379467 | -0.178884907 | 0.858028074 | 0.987065099 |
| 0.35559094 | 0.178880636 | 0.858031428 | 0.987065099 |
| 0.227428771 | 0.178714972 | 0.858161512 | 0.987163001 |
| 0.325225055 | -0.178674453 | 0.85819333 | 0.987163001 |
| 0.316917423 | 0.178570509 | 0.858274952 | 0.987163001 |
| 1.135954284 | -0.178567149 | 0.858277591 | 0.987163001 |
| 0.23951167 | 0.178542715 | 0.858296778 | 0.987163001 |
| 0.208041038 | 0.178531406 | 0.858305659 | 0.987163001 |
| 2.065391066 | 0.17848891 | 0.85833903 | 0.987163001 |
| 0.160691805 | 0.178487426 | 0.858340196 | 0.987163001 |
| 0.254490689 | -0.178477901 | 0.858347675 | 0.987163001 |
| 0.337359557 | -0.178463061 | 0.858359329 | 0.987163001 |
| 0.155628122 | -0.178403966 | 0.858405735 | 0.987171135 |
| 0.497251501 | 0.178389483 | 0.858417109 | 0.987171135 |
| 2.698122207 | 0.17828812 | 0.858496708 | 0.987171135 |
| 2.089972413 | -0.17825983 | 0.858518925 | 0.987171135 |
| 1.197109074 | 0.178248304 | 0.858527976 | 0.987171135 |
| 1.527952822 | -0.178244775 | 0.858530747 | 0.987171135 |
| 2.703000792 | -0.1782343 | 0.858538973 | 0.987171135 |
| 0.427410341 | 0.178194514 | 0.858570218 | 0.987171135 |
| 0.347165718 | 0.178154012 | 0.858602025 | 0.987171135 |
| 3.236806695 | 0.178144876 | 0.8586092 | 0.987171135 |
| 0.907084101 | -0.178059244 | 0.858676449 | 0.987190446 |

| | | | |
|---|---|---|---|
| 0.335617314 | 0.178052602 | 0.858681666 | 0.987190446 |
| 2.779168354 | -0.178030736 | 0.858698837 | 0.987190446 |
| 0.394619475 | 0.177962778 | 0.858752208 | 0.987223888 |
| 0.585009014 | 0.177871996 | 0.858823504 | 0.987269799 |
| 1.554482935 | 0.177841059 | 0.858847801 | 0.987269799 |
| 3.229612798 | -0.177782503 | 0.858893789 | 0.987269799 |
| 0.365567489 | -0.177718464 | 0.858944084 | 0.987269799 |
| 0.2326776 | -0.177703451 | 0.858955875 | 0.987269799 |
| 2.072513313 | 0.177664407 | 0.85898654 | 0.987269799 |
| 0.334789032 | -0.177651769 | 0.858996466 | 0.987269799 |
| 0.390663278 | 0.177592758 | 0.859042812 | 0.987269799 |
| 2.689216423 | 0.177564268 | 0.859065189 | 0.987269799 |
| 0.248534417 | -0.177535628 | 0.859087682 | 0.987269799 |
| 0.197974194 | -0.17750521 | 0.859111573 | 0.987269799 |
| 0.275434314 | 0.177492077 | 0.859121888 | 0.987269799 |
| 0.172712462 | 0.177461556 | 0.85914586 | 0.987269799 |
| 0.423410599 | 0.177424609 | 0.859174879 | 0.987269799 |
| 0.44885601 | -0.17740251 | 0.859192236 | 0.987269799 |
| 0.116425711 | -0.17733735 | 0.859243415 | 0.987269799 |
| 0.60950709 | 0.177304356 | 0.85926933 | 0.987269799 |
| 0.187736075 | -0.177283555 | 0.859285668 | 0.987269799 |
| 1.205112757 | 0.177276739 | 0.859291021 | 0.987269799 |
| 2.116785258 | -0.177269152 | 0.85929698 | 0.987269799 |
| 1.177317588 | -0.1772493 | 0.859312573 | 0.987269799 |
| 0.289801473 | 0.177199232 | 0.859351899 | 0.987269799 |
| 0.404950513 | -0.177115897 | 0.859417355 | 0.987269799 |
| 0.483201382 | -0.177110681 | 0.859421453 | 0.987269799 |
| 2.680611469 | 0.177062154 | 0.859459569 | 0.987269799 |
| 0.407394 | -0.177027767 | 0.859486579 | 0.987269799 |
| 1.570086118 | -0.176995871 | 0.859511633 | 0.987269799 |
| 0.457387364 | 0.176902244 | 0.859585176 | 0.987269799 |
| 0.710936892 | 0.176874675 | 0.859606832 | 0.987269799 |
| 0.337258342 | 0.17685121 | 0.859625263 | 0.987269799 |
| 0.593405513 | -0.176832991 | 0.859639574 | 0.987269799 |
| 0.922981382 | 0.17682068 | 0.859649245 | 0.987269799 |
| 3.228307209 | -0.176730856 | 0.859719803 | 0.987269799 |
| 0.659947486 | -0.176723363 | 0.859725689 | 0.987269799 |
| 1.092444329 | -0.176712383 | 0.859734314 | 0.987269799 |
| 0.474525169 | -0.17666431 | 0.859772076 | 0.987269799 |
| 1.320745946 | -0.176545538 | 0.859865376 | 0.987269799 |
| 0.459463712 | -0.176483653 | 0.85991399 | 0.987269799 |
| 0.460966008 | 0.176470562 | 0.859924274 | 0.987269799 |
| 0.121823834 | -0.176466814 | 0.859927218 | 0.987269799 |
| 0.190308157 | -0.176459324 | 0.859933102 | 0.987269799 |
| 1.093133695 | -0.176418631 | 0.859965069 | 0.987269799 |

| | | | |
|---|---|---|---|
| 0.353862207 | 0.176414622 | 0.859968218 | 0.987269799 |
| 0.309361713 | 0.176391555 | 0.859986339 | 0.987269799 |
| 0.4770501 | -0.176373463 | 0.860000551 | 0.987269799 |
| 1.725485188 | 0.176348894 | 0.860019852 | 0.987269799 |
| 0.148584912 | -0.176319743 | 0.860042752 | 0.987269799 |
| 0.20015278 | -0.176307734 | 0.860052187 | 0.987269799 |
| 0.16048805 | -0.176254404 | 0.860094082 | 0.987269799 |
| 0.286670667 | -0.176237913 | 0.860107037 | 0.987269799 |
| 0.213827973 | 0.17623039 | 0.860112947 | 0.987269799 |
| 0.501149443 | 0.176229849 | 0.860113371 | 0.987269799 |
| 0.367454593 | -0.176213067 | 0.860126556 | 0.987269799 |
| 1.074767997 | -0.176193238 | 0.860142133 | 0.987269799 |
| 0.575348138 | 0.176190872 | 0.860143992 | 0.987269799 |
| 0.279670899 | 0.176150831 | 0.860175448 | 0.987269799 |
| 0.484795256 | -0.176149829 | 0.860176235 | 0.987269799 |
| 0.257240984 | -0.17603426 | 0.860267027 | 0.987346134 |
| 2.084931976 | 0.175939392 | 0.860341558 | 0.987379679 |
| 1.672522902 | -0.17591141 | 0.860363541 | 0.987379679 |
| 0.159295227 | -0.175904322 | 0.86036911 | 0.987379679 |
| 0.276707391 | 0.175855495 | 0.86040747 | 0.987395832 |
| 0.347738738 | -0.175747177 | 0.86049257 | 0.987435855 |
| 0.539546705 | -0.175714487 | 0.860518254 | 0.987435855 |
| 0.09064122 | 0.175706139 | 0.860524812 | 0.987435855 |
| 0.611590476 | -0.17562702 | 0.860586974 | 0.987435855 |
| 0.079892062 | -0.175544986 | 0.860651426 | 0.987435855 |
| 0.234291321 | 0.17552687 | 0.860665659 | 0.987435855 |
| 0.29095584 | 0.175519865 | 0.860671163 | 0.987435855 |
| 1.670222995 | -0.1755042 | 0.86068347 | 0.987435855 |
| 1.317359091 | -0.175483774 | 0.86069952 | 0.987435855 |
| 2.032335155 | 0.175472765 | 0.860708169 | 0.987435855 |
| 3.23154196 | 0.175471076 | 0.860709496 | 0.987435855 |
| 0.546039198 | 0.175242827 | 0.860888834 | 0.987588425 |
| 0.235567337 | 0.175239987 | 0.860891066 | 0.987588425 |
| 1.656958986 | 0.17519557 | 0.860925965 | 0.987594247 |
| 0.408120604 | -0.175138208 | 0.860971037 | 0.987594247 |
| 0.242722536 | -0.175098719 | 0.861002065 | 0.987594247 |
| 1.466158946 | -0.175083947 | 0.861013672 | 0.987594247 |
| 1.672551442 | -0.17507104 | 0.861023814 | 0.987594247 |
| 2.213265023 | -0.175048044 | 0.861041882 | 0.987594247 |
| 2.710536756 | 0.174963045 | 0.861108672 | 0.98762829 |
| 0.492757784 | -0.174939986 | 0.86112679 | 0.98762829 |
| 1.138728717 | -0.17491645 | 0.861145284 | 0.98762829 |
| 3.230011327 | -0.174886272 | 0.861168997 | 0.98762829 |
| 0.345130445 | 0.174838391 | 0.861206621 | 0.98762829 |
| 1.229748138 | 0.174791012 | 0.861243851 | 0.98762829 |

| | | | |
| --- | --- | --- | --- |
| 0.079905135 | 0.174680847 | 0.861330418 | 0.98762829 |
| 0.490438141 | 0.174676874 | 0.86133354 | 0.98762829 |
| 1.218748093 | -0.174665026 | 0.86134285 | 0.98762829 |
| 0.505720946 | 0.174654585 | 0.861351055 | 0.98762829 |
| 1.64147106 | 0.174626678 | 0.861372985 | 0.98762829 |
| 2.791453999 | -0.174608342 | 0.861387394 | 0.98762829 |
| 1.811018843 | 0.174466991 | 0.86149847 | 0.98762829 |
| 0.377095952 | -0.174466 | 0.861499249 | 0.98762829 |
| 2.805306071 | -0.174427812 | 0.861529259 | 0.98762829 |
| 0.270922718 | 0.174382211 | 0.861565094 | 0.98762829 |
| 0.460975652 | 0.1743606 | 0.861582077 | 0.98762829 |
| 1.224858193 | 0.174359228 | 0.861583155 | 0.98762829 |
| 1.57938516 | 0.174347975 | 0.861591998 | 0.98762829 |
| 1.541009388 | -0.174291559 | 0.861636332 | 0.98762829 |
| 0.220912012 | 0.17428259 | 0.861643381 | 0.98762829 |
| 2.657954258 | 0.174206158 | 0.861703446 | 0.98762829 |
| 0.257846982 | 0.174168998 | 0.86173265 | 0.98762829 |
| 2.658013962 | 0.17415241 | 0.861745686 | 0.98762829 |
| 0.555482402 | 0.174152287 | 0.861745782 | 0.98762829 |
| 1.329419282 | 0.174102188 | 0.861785153 | 0.98762829 |
| 0.488014754 | -0.174045542 | 0.861829671 | 0.98762829 |
| 1.131815543 | -0.174037434 | 0.861836043 | 0.98762829 |
| 0.096877201 | -0.174033641 | 0.861839024 | 0.98762829 |
| 0.191607632 | 0.173916751 | 0.861930888 | 0.98762829 |
| 0.790453837 | 0.173883688 | 0.861956872 | 0.98762829 |
| 2.099351995 | -0.173789875 | 0.862030602 | 0.98762829 |
| 0.20596837 | 0.17374955 | 0.862062295 | 0.98762829 |
| 0.186253309 | -0.173730382 | 0.862077359 | 0.98762829 |
| 1.538752827 | -0.173649543 | 0.862140893 | 0.98762829 |
| 1.147538947 | -0.173581372 | 0.862194473 | 0.98762829 |
| 1.116533839 | -0.173580367 | 0.862195263 | 0.98762829 |
| 0.117101452 | -0.173567605 | 0.862205293 | 0.98762829 |
| 2.15907536 | -0.173465639 | 0.862285435 | 0.98762829 |
| 1.079056269 | 0.173423249 | 0.862318752 | 0.98762829 |
| 0.535312389 | -0.173388367 | 0.862346168 | 0.98762829 |
| 0.295328813 | 0.173385194 | 0.862348662 | 0.98762829 |
| 2.523596406 | -0.173380849 | 0.862352077 | 0.98762829 |
| 1.417540784 | -0.173284555 | 0.862427763 | 0.98762829 |
| 0.4029033 | 0.173270708 | 0.862438647 | 0.98762829 |
| 0.415398061 | -0.173227904 | 0.862472291 | 0.98762829 |
| 0.228151131 | 0.173220408 | 0.862478183 | 0.98762829 |
| 0.200452053 | 0.173211073 | 0.86248552 | 0.98762829 |
| 1.635855233 | -0.173203387 | 0.862491562 | 0.98762829 |
| 0.53508129 | -0.173141278 | 0.86254038 | 0.98762829 |
| 0.106455297 | -0.17307628 | 0.862591469 | 0.98762829 |

| | | | |
|---|---|---|---|
| 2.686885757 | -0.173052852 | 0.862609885 | 0.98762829 |
| 0.215690723 | -0.173036528 | 0.862622716 | 0.98762829 |
| 0.398308485 | -0.17302571 | 0.862631219 | 0.98762829 |
| 0.428645069 | 0.173013755 | 0.862640616 | 0.98762829 |
| 1.52547473 | -0.172923945 | 0.86271121 | 0.98762829 |
| 0.260970082 | -0.172919695 | 0.86271455 | 0.98762829 |
| 0.753754652 | 0.172906983 | 0.862724543 | 0.98762829 |
| 0.346531289 | 0.17290386 | 0.862726998 | 0.98762829 |
| 0.277603056 | 0.172847389 | 0.862771386 | 0.98762829 |
| 0.248121201 | -0.172844239 | 0.862773863 | 0.98762829 |
| 0.492118535 | 0.172823506 | 0.86279016 | 0.98762829 |
| 1.033880698 | 0.172795895 | 0.862811864 | 0.98762829 |
| 0.526964377 | -0.172776552 | 0.862827069 | 0.98762829 |
| 0.210024743 | -0.17275685 | 0.862842556 | 0.98762829 |
| 2.689683951 | -0.172751625 | 0.862846663 | 0.98762829 |
| 0.938117689 | -0.172660638 | 0.862918185 | 0.98762829 |
| 3.229914878 | 0.172599603 | 0.862966164 | 0.98762829 |
| 0.269398264 | 0.172573349 | 0.862986802 | 0.98762829 |
| 0.584865312 | -0.17251819 | 0.863030162 | 0.98762829 |
| 2.693163252 | 0.17251023 | 0.86303642 | 0.98762829 |
| 1.765574632 | -0.172509517 | 0.86303698 | 0.98762829 |
| 2.050420731 | -0.172508577 | 0.863037719 | 0.98762829 |
| 1.596868449 | 0.172504189 | 0.863041168 | 0.98762829 |
| 0.085937675 | -0.172502062 | 0.86304284 | 0.98762829 |
| 0.718043414 | -0.172495187 | 0.863048245 | 0.98762829 |
| 0.883778214 | -0.172375532 | 0.863142307 | 0.98762829 |
| 0.521792441 | 0.17237402 | 0.863143495 | 0.98762829 |
| 1.550848026 | 0.172364144 | 0.863151259 | 0.98762829 |
| 0.31939936 | -0.172356538 | 0.863157239 | 0.98762829 |
| 1.620071837 | -0.172318387 | 0.86318723 | 0.98762829 |
| 0.419871792 | -0.172254396 | 0.863237535 | 0.98762829 |
| 2.10805491 | 0.172213731 | 0.863269504 | 0.98762829 |
| 1.126509123 | 0.17213969 | 0.86332771 | 0.98762829 |
| 3.234006533 | 0.172138442 | 0.863328692 | 0.98762829 |
| 0.392674155 | 0.172107981 | 0.863352638 | 0.98762829 |
| 0.409971825 | -0.172097414 | 0.863360946 | 0.98762829 |
| 2.718981122 | -0.172084477 | 0.863371116 | 0.98762829 |
| 1.230525802 | 0.172034117 | 0.863410707 | 0.98762829 |
| 1.381304135 | -0.171998344 | 0.863438831 | 0.98762829 |
| 2.099978045 | 0.171936125 | 0.863487746 | 0.98762829 |
| 0.352536415 | 0.171907842 | 0.863509981 | 0.98762829 |
| 0.270282665 | -0.171905622 | 0.863511727 | 0.98762829 |
| 0.692279806 | -0.171903612 | 0.863513307 | 0.98762829 |
| 0.330502674 | 0.171901005 | 0.863515357 | 0.98762829 |
| 0.399936295 | -0.171839729 | 0.863563531 | 0.98762829 |

| | | | |
|---|---|---|---|
| 0.629917873 | 0.171831661 | 0.863569874 | 0.98762829 |
| 1.112115177 | -0.171824823 | 0.86357525 | 0.98762829 |
| 0.544413054 | 0.171823534 | 0.863576263 | 0.98762829 |
| 0.532995731 | -0.17181447 | 0.863583389 | 0.98762829 |
| 1.258552434 | -0.171783664 | 0.863607609 | 0.98762829 |
| 0.297479097 | -0.17175751 | 0.863628171 | 0.98762829 |
| 0.752423668 | -0.171715018 | 0.863661578 | 0.98762829 |
| 2.797530949 | 0.171702678 | 0.86367128 | 0.98762829 |
| 0.482320864 | -0.171668265 | 0.863698336 | 0.98762829 |
| 1.18551111 | 0.171613581 | 0.863741329 | 0.98762829 |
| 3.232183236 | 0.171608522 | 0.863745307 | 0.98762829 |
| 0.270734726 | 0.171586746 | 0.863762428 | 0.98762829 |
| 0.133028574 | -0.171576924 | 0.86377015 | 0.98762829 |
| 0.764263752 | -0.171533382 | 0.863804384 | 0.98762829 |
| 0.245445538 | -0.171528503 | 0.863808221 | 0.98762829 |
| 0.370170019 | 0.171506427 | 0.863825578 | 0.98762829 |
| 0.363971164 | 0.171438753 | 0.863878785 | 0.98762829 |
| 0.210802579 | -0.171415398 | 0.863897148 | 0.98762829 |
| 1.632767001 | 0.171411653 | 0.863900093 | 0.98762829 |
| 3.23115888 | 0.171334746 | 0.863960561 | 0.98762829 |
| 2.686918538 | 0.171322947 | 0.863969838 | 0.98762829 |
| 2.077353683 | 0.171266071 | 0.864014558 | 0.98762829 |
| 0.118087237 | -0.171229759 | 0.864043109 | 0.98762829 |
| 1.277622753 | -0.171198322 | 0.864067827 | 0.98762829 |
| 0.26231245 | 0.171184618 | 0.864078602 | 0.98762829 |
| 3.233056223 | 0.171103594 | 0.86414231 | 0.98762829 |
| 1.17605978 | -0.171094483 | 0.864149474 | 0.98762829 |
| 1.17605978 | -0.171094483 | 0.864149474 | 0.98762829 |
| 1.17605978 | -0.171094483 | 0.864149474 | 0.98762829 |
| 1.17605978 | -0.171094483 | 0.864149474 | 0.98762829 |
| 0.197274242 | 0.171085502 | 0.864156535 | 0.98762829 |
| 0.978666341 | -0.170977119 | 0.864241757 | 0.98766791 |
| 2.075221525 | 0.17096297 | 0.864252882 | 0.98766791 |
| 3.230935325 | 0.170929863 | 0.864278915 | 0.98766791 |
| 0.51897752 | 0.17090385 | 0.86429937 | 0.98766791 |
| 0.300300744 | 0.170886944 | 0.864312662 | 0.98766791 |
| 2.396902763 | 0.170844085 | 0.864346364 | 0.987672278 |
| 3.237123132 | 0.170802795 | 0.864378832 | 0.987672278 |
| 2.688648746 | 0.170738469 | 0.864429413 | 0.987672278 |
| 1.335301596 | 0.170706464 | 0.86445458 | 0.987672278 |
| 2.709391078 | 0.170700379 | 0.864459365 | 0.987672278 |
| 1.595818547 | -0.170696725 | 0.864462238 | 0.987672278 |
| 0.121825922 | 0.170663162 | 0.86448863 | 0.987674677 |
| 1.762171091 | -0.170625802 | 0.864518008 | 0.987680487 |
| 1.103952243 | 0.170592213 | 0.864544421 | 0.98768291 |

| | | | |
|---|---|---|---|
| 1.637163685 | -0.170521059 | 0.864600374 | 0.987719079 |
| 0.092876984 | 0.170351444 | 0.864733756 | 0.987843698 |
| 2.142141377 | 0.170269729 | 0.864798016 | 0.987877523 |
| 1.127292705 | -0.170249147 | 0.864814202 | 0.987877523 |
| 0.453634634 | 0.170217179 | 0.864839342 | 0.987877523 |
| 3.241078864 | -0.170086952 | 0.864941755 | 0.987877523 |
| 0.701069941 | 0.169989913 | 0.86501807 | 0.987877523 |
| 1.618758486 | 0.169978684 | 0.865026901 | 0.987877523 |
| 1.071792723 | 0.169942366 | 0.865055462 | 0.987877523 |
| 0.418018019 | -0.169872097 | 0.865110725 | 0.987877523 |
| 0.367933883 | -0.169863954 | 0.865117129 | 0.987877523 |
| 0.44607881 | 0.169820582 | 0.86515124 | 0.987877523 |
| 2.679093753 | 0.169813564 | 0.865156759 | 0.987877523 |
| 0.373640358 | 0.16978426 | 0.865179806 | 0.987877523 |
| 0.21867842 | -0.169715386 | 0.865233974 | 0.987877523 |
| 0.406764418 | 0.169699128 | 0.86524676 | 0.987877523 |
| 2.057153081 | 0.169690137 | 0.865253831 | 0.987877523 |
| 0.323898664 | 0.169650356 | 0.865285118 | 0.987877523 |
| 1.193454005 | 0.169634476 | 0.865297608 | 0.987877523 |
| 1.659204612 | -0.16962705 | 0.865303448 | 0.987877523 |
| 0.187297702 | 0.169618716 | 0.865310003 | 0.987877523 |
| 1.047016758 | 0.169617722 | 0.865310784 | 0.987877523 |
| 0.248166666 | 0.169592959 | 0.86533026 | 0.987877523 |
| 0.393278701 | -0.169563184 | 0.865353678 | 0.987877523 |
| 0.243840167 | 0.169513991 | 0.865392368 | 0.987877523 |
| 3.232737629 | -0.169497024 | 0.865405713 | 0.987877523 |
| 1.626158315 | 0.169453654 | 0.865439823 | 0.987877523 |
| 2.049887715 | -0.169394192 | 0.865486592 | 0.987877523 |
| 0.29301184 | 0.169300784 | 0.865560059 | 0.987877523 |
| 0.29163315 | 0.16921696 | 0.86562599 | 0.987877523 |
| 0.262823811 | -0.169153257 | 0.865676095 | 0.987877523 |
| 3.230386721 | -0.169116861 | 0.865704723 | 0.987877523 |
| 0.46811017 | -0.169047427 | 0.865759337 | 0.987877523 |
| 0.413360247 | -0.169009914 | 0.865788843 | 0.987877523 |
| 0.306603654 | -0.168988735 | 0.865805502 | 0.987877523 |
| 0.126036076 | 0.168963407 | 0.865825425 | 0.987877523 |
| 0.422404702 | 0.168902899 | 0.865873019 | 0.987877523 |
| 0.169178512 | -0.168896339 | 0.865878179 | 0.987877523 |
| 0.566152547 | -0.168894962 | 0.865879262 | 0.987877523 |
| 0.287396235 | -0.168827435 | 0.865932378 | 0.987877523 |
| 0.100121372 | -0.168790164 | 0.865961695 | 0.987877523 |
| 0.195910429 | -0.168783557 | 0.865966892 | 0.987877523 |
| 0.566009483 | 0.168750361 | 0.865993004 | 0.987877523 |
| 1.125887067 | 0.168700433 | 0.866032278 | 0.987877523 |
| 1.15006264 | -0.168698483 | 0.866033812 | 0.987877523 |

| | | | |
|---|---|---|---|
| 1.232364929 | 0.168670316 | 0.866055969 | 0.987877523 |
| 0.236283668 | 0.168636671 | 0.866082435 | 0.987877523 |
| 2.712801775 | -0.168593639 | 0.866116284 | 0.987877523 |
| 0.244045846 | -0.168589345 | 0.866119662 | 0.987877523 |
| 0.853410056 | 0.168578638 | 0.866128084 | 0.987877523 |
| 2.644500511 | 0.168518739 | 0.866175203 | 0.987877523 |
| 2.644500511 | 0.168518739 | 0.866175203 | 0.987877523 |
| 0.182635409 | 0.168515895 | 0.86617744 | 0.987877523 |
| 2.156663132 | -0.168515865 | 0.866177464 | 0.987877523 |
| 1.112267034 | 0.168510259 | 0.866181874 | 0.987877523 |
| 0.257723069 | 0.168474393 | 0.866210087 | 0.987877523 |
| 3.230850182 | 0.168443825 | 0.866234133 | 0.987877523 |
| 2.681402216 | -0.168435852 | 0.866240405 | 0.987877523 |
| 0.128821241 | -0.168428187 | 0.866246435 | 0.987877523 |
| 0.680020612 | 0.168383468 | 0.866281613 | 0.987877523 |
| 0.714827885 | -0.168360756 | 0.86629948 | 0.987877523 |
| 1.118921802 | 0.168301626 | 0.866345995 | 0.987877523 |
| 0.138060703 | -0.16828758 | 0.866357044 | 0.987877523 |
| 0.185671229 | 0.168285003 | 0.866359071 | 0.987877523 |
| 1.04220668 | -0.168255156 | 0.866382551 | 0.987877523 |
| 0.660811387 | 0.168237336 | 0.86639657 | 0.987877523 |
| 3.233034631 | 0.168237122 | 0.866396738 | 0.987877523 |
| 0.845633734 | 0.16823238 | 0.866400468 | 0.987877523 |
| 0.302254035 | 0.168204518 | 0.866422387 | 0.987877523 |
| 3.236661218 | 0.168196209 | 0.866428924 | 0.987877523 |
| 2.156230191 | -0.168133745 | 0.866478062 | 0.987877523 |
| 2.655878124 | -0.168132245 | 0.866479243 | 0.987877523 |
| 0.400136371 | -0.16808433 | 0.866516937 | 0.987877523 |
| 0.22036153 | -0.168035212 | 0.866555578 | 0.987877523 |
| 1.586222854 | 0.167996508 | 0.866586027 | 0.987877523 |
| 1.224391862 | 0.167983983 | 0.86659588 | 0.987877523 |
| 0.619881419 | 0.167976956 | 0.866601408 | 0.987877523 |
| 2.115870383 | -0.16796609 | 0.866609957 | 0.987877523 |
| 0.532520024 | 0.167857521 | 0.866695369 | 0.98790101 |
| 0.516826174 | 0.167844981 | 0.866705235 | 0.98790101 |
| 0.362957324 | 0.167811161 | 0.866731842 | 0.98790101 |
| 2.712181171 | -0.167808997 | 0.866733544 | 0.98790101 |
| 2.715712186 | 0.167733313 | 0.866793088 | 0.98790101 |
| 0.526504048 | 0.167731745 | 0.866794321 | 0.98790101 |
| 1.202722626 | 0.167723707 | 0.866800645 | 0.98790101 |
| 0.398862671 | 0.167621956 | 0.866880697 | 0.987935116 |
| 0.396820711 | -0.16761941 | 0.8668827 | 0.987935116 |
| 2.072356184 | -0.167592997 | 0.866903481 | 0.987935116 |
| 0.465598134 | -0.16754267 | 0.866943076 | 0.987935116 |
| 2.703426293 | 0.167531247 | 0.866952064 | 0.987935116 |

| | | | |
|---|---|---|---|
| 0.266661386 | 0.167474457 | 0.866996744 | 0.987958341 |
| 0.772722071 | 0.167417971 | 0.867041186 | 0.98797717 |
| 0.289249959 | 0.167320746 | 0.867117681 | 0.98797717 |
| 0.545803655 | -0.167297407 | 0.867136045 | 0.98797717 |
| 3.237940901 | 0.167216235 | 0.86719991 | 0.98797717 |
| 2.654026131 | -0.167211356 | 0.867203749 | 0.98797717 |
| 1.239021634 | 0.167168804 | 0.86723723 | 0.98797717 |
| 0.240498023 | -0.167156807 | 0.867246669 | 0.98797717 |
| 1.035717129 | 0.167125551 | 0.867271262 | 0.98797717 |
| 0.555592901 | 0.167124112 | 0.867272395 | 0.98797717 |
| 2.14766324 | 0.167117017 | 0.867277977 | 0.98797717 |
| 0.536325818 | -0.167088108 | 0.867300723 | 0.98797717 |
| 3.227652293 | -0.167049159 | 0.867331369 | 0.98797717 |
| 0.120158043 | -0.167016322 | 0.867357207 | 0.98797717 |
| 0.188622862 | 0.166996642 | 0.867372691 | 0.98797717 |
| 0.666044346 | -0.166978034 | 0.867387333 | 0.98797717 |
| 0.633545258 | -0.1669144 | 0.867437403 | 0.98797717 |
| 0.253842505 | 0.166859726 | 0.867480423 | 0.98797717 |
| 0.635010694 | 0.166849635 | 0.867488363 | 0.98797717 |
| 1.670631737 | 0.166833633 | 0.867500954 | 0.98797717 |
| 1.644578459 | 0.166810489 | 0.867519165 | 0.98797717 |
| 2.679179709 | 0.166793145 | 0.867532812 | 0.98797717 |
| 1.12858425 | -0.166774021 | 0.867547861 | 0.98797717 |
| 0.404320479 | -0.166713007 | 0.867595871 | 0.987978139 |
| 0.273186983 | 0.166668183 | 0.867631142 | 0.987978139 |
| 0.514954764 | 0.16659564 | 0.867688225 | 0.987978139 |
| 2.145347328 | 0.166583921 | 0.867697446 | 0.987978139 |
| 1.617475358 | -0.166545185 | 0.867727927 | 0.987978139 |
| 2.666356244 | 0.166530708 | 0.867739319 | 0.987978139 |
| 1.103959443 | 0.166494273 | 0.86776799 | 0.987978139 |
| 2.095799087 | -0.16646292 | 0.867792661 | 0.987978139 |
| 0.103008076 | 0.166450505 | 0.867802431 | 0.987978139 |
| 2.146191486 | -0.166438387 | 0.867811967 | 0.987978139 |
| 1.11932073 | 0.166410355 | 0.867834025 | 0.987978139 |
| 0.13930385 | -0.166390763 | 0.867849443 | 0.987978139 |
| 1.175088574 | 0.166349037 | 0.867882277 | 0.987978139 |
| 2.107753096 | -0.166340612 | 0.867888907 | 0.987978139 |
| 0.478759735 | 0.16623127 | 0.867974952 | 0.988012437 |
| 2.032127178 | -0.16621674 | 0.867986386 | 0.988012437 |
| 0.301962262 | 0.166196578 | 0.868002253 | 0.988012437 |
| 1.717892036 | -0.166178805 | 0.868016239 | 0.988012437 |
| 2.072048786 | 0.166126591 | 0.868057328 | 0.988031546 |
| 1.154239237 | -0.16608809 | 0.868087627 | 0.988038372 |
| 1.217419673 | 0.165931227 | 0.868211073 | 0.988147801 |
| 2.729589468 | -0.165904154 | 0.868232378 | 0.988147801 |

| | | | |
| --- | --- | --- | --- |
| 1.71999487 | -0.165795263 | 0.868318074 | 0.98821767 |
| 1.160933181 | -0.165741161 | 0.868360652 | 0.988225051 |
| 1.584528439 | -0.165703098 | 0.868390608 | 0.988225051 |
| 1.48753166 | -0.165694369 | 0.868397477 | 0.988225051 |
| 0.117644345 | -0.165624814 | 0.868452218 | 0.988225918 |
| 1.422481103 | -0.165596727 | 0.868474323 | 0.988225918 |
| 1.102581117 | -0.165570403 | 0.868495041 | 0.988225918 |
| 3.228579018 | -0.165554012 | 0.868507941 | 0.988225918 |
| 0.130345747 | -0.165538984 | 0.868519768 | 0.988225918 |
| 0.506585333 | 0.16550627 | 0.868545515 | 0.988227558 |
| 1.140500432 | 0.165471032 | 0.868573249 | 0.988231458 |
| 0.182733473 | -0.165372519 | 0.868650783 | 0.988289512 |
| 0.259271585 | 0.165344433 | 0.868672888 | 0.988289512 |
| 1.594101407 | 0.165298435 | 0.868709091 | 0.988303045 |
| 3.236150877 | -0.16522544 | 0.868766543 | 0.988340751 |
| 0.131851767 | 0.165180052 | 0.868802266 | 0.988350301 |
| 0.347356974 | 0.165148326 | 0.868827237 | 0.988350301 |
| 0.120168046 | -0.16510487 | 0.86886144 | 0.988350301 |
| 0.26222301 | -0.164981928 | 0.868958206 | 0.988350301 |
| 2.080974474 | -0.164973761 | 0.868964634 | 0.988350301 |
| 0.26164189 | 0.164942025 | 0.868989614 | 0.988350301 |
| 1.615464015 | 0.164806334 | 0.869096418 | 0.988350301 |
| 2.781238583 | 0.164805384 | 0.869097166 | 0.988350301 |
| 2.113709102 | -0.164794678 | 0.869105593 | 0.988350301 |
| 2.645198016 | -0.164744172 | 0.869145347 | 0.988350301 |
| 0.603245792 | 0.164732017 | 0.869154915 | 0.988350301 |
| 2.132957573 | -0.164686456 | 0.869190778 | 0.988350301 |
| 0.505630087 | -0.164677579 | 0.869197765 | 0.988350301 |
| 0.424984815 | -0.164572995 | 0.869280088 | 0.988350301 |
| 0.582637508 | -0.164550542 | 0.869297762 | 0.988350301 |
| 1.676625494 | 0.164546797 | 0.86930071 | 0.988350301 |
| 0.284858826 | -0.164538816 | 0.869306992 | 0.988350301 |
| 0.922874448 | 0.164536288 | 0.869308982 | 0.988350301 |
| 0.922874448 | 0.164536288 | 0.869308982 | 0.988350301 |
| 1.184365503 | -0.164507447 | 0.869331685 | 0.988350301 |
| 0.215521066 | 0.164473789 | 0.869358179 | 0.988350301 |
| 1.580850788 | -0.164375317 | 0.869435693 | 0.988350301 |
| 0.342149445 | -0.164360236 | 0.869447565 | 0.988350301 |
| 0.279766519 | -0.164342274 | 0.869461704 | 0.988350301 |
| 0.460427882 | -0.164276522 | 0.869513464 | 0.988350301 |
| 0.541973026 | -0.164263551 | 0.869523674 | 0.988350301 |
| 1.157600318 | -0.164186593 | 0.869584255 | 0.988350301 |
| 0.19108289 | -0.164093064 | 0.869657882 | 0.988350301 |
| 2.059403915 | -0.164083281 | 0.869665583 | 0.988350301 |
| 1.128043055 | -0.16403322 | 0.869704992 | 0.988350301 |

| | | | |
|---|---|---|---|
| 0.700302539 | 0.164028686 | 0.869708561 | 0.988350301 |
| 0.128729756 | -0.163955737 | 0.869765989 | 0.988350301 |
| 0.324349644 | 0.163937114 | 0.86978065 | 0.988350301 |
| 1.671440329 | -0.163925742 | 0.869789602 | 0.988350301 |
| 2.137706994 | -0.163893509 | 0.869814977 | 0.988350301 |
| 0.267256192 | -0.163863801 | 0.869838365 | 0.988350301 |
| 0.768505562 | 0.163830638 | 0.869864472 | 0.988350301 |
| 2.672452878 | -0.163792622 | 0.8698944 | 0.988350301 |
| 0.50148598 | 0.163767393 | 0.869914261 | 0.988350301 |
| 0.744571806 | 0.163761194 | 0.869919142 | 0.988350301 |
| 0.247898118 | -0.163708075 | 0.86996096 | 0.988350301 |
| 3.236441325 | 0.163702611 | 0.869965262 | 0.988350301 |
| 1.605496665 | 0.163687255 | 0.869977351 | 0.988350301 |
| 3.227084828 | -0.163657259 | 0.870000966 | 0.988350301 |
| 1.704369779 | 0.163628399 | 0.870023687 | 0.988350301 |
| 0.30888712 | 0.163583666 | 0.870058904 | 0.988350301 |
| 2.044522631 | 0.163561828 | 0.870076097 | 0.988350301 |
| 0.799559301 | -0.163544667 | 0.870089608 | 0.988350301 |
| 2.74842692 | 0.163451763 | 0.87016275 | 0.988350301 |
| 1.130735897 | -0.163412786 | 0.870193436 | 0.988350301 |
| 0.073365563 | 0.163389096 | 0.870212088 | 0.988350301 |
| 0.696566465 | 0.163388844 | 0.870212286 | 0.988350301 |
| 3.228235733 | 0.163292884 | 0.870287836 | 0.988350301 |
| 1.09966569 | -0.16327436 | 0.87030242 | 0.988350301 |
| 2.071142811 | -0.163263029 | 0.870311342 | 0.988350301 |
| 2.684767102 | 0.163045677 | 0.870482471 | 0.988350301 |
| 3.230142705 | 0.163036721 | 0.870489523 | 0.988350301 |
| 0.260385058 | -0.162962815 | 0.870547713 | 0.988350301 |
| 1.180720122 | 0.162890065 | 0.870604993 | 0.988350301 |
| 2.155820763 | 0.162881721 | 0.870611564 | 0.988350301 |
| 3.233524055 | -0.162873647 | 0.87061792 | 0.988350301 |
| 0.298487792 | -0.162833926 | 0.870649196 | 0.988350301 |
| 2.701033812 | -0.162822778 | 0.870657974 | 0.988350301 |
| 0.595520592 | 0.162819918 | 0.870660226 | 0.988350301 |
| 1.164277702 | 0.162778503 | 0.870692835 | 0.988350301 |
| 0.650866654 | 0.162760827 | 0.870706753 | 0.988350301 |
| 1.647241351 | 0.162732725 | 0.870728879 | 0.988350301 |
| 2.694235486 | -0.162731234 | 0.870730053 | 0.988350301 |
| 2.063241056 | 0.16271244 | 0.870744852 | 0.988350301 |
| 1.036363204 | 0.162691811 | 0.870761095 | 0.988350301 |
| 0.351990536 | 0.162659116 | 0.870786839 | 0.988350301 |
| 0.463578182 | -0.16264889 | 0.870794891 | 0.988350301 |
| 3.233454806 | 0.162619669 | 0.8708179 | 0.988350301 |
| 0.17651827 | -0.162526493 | 0.870891267 | 0.988350301 |
| 0.560279445 | 0.162505636 | 0.870907691 | 0.988350301 |

| | | | |
|---|---|---|---|
| 3.232937336 | 0.162474345 | 0.87093233 | 0.988350301 |
| 0.211787969 | 0.162465179 | 0.870939547 | 0.988350301 |
| 0.085030323 | 0.162360436 | 0.871022025 | 0.988350301 |
| 0.199700525 | -0.162322067 | 0.871052238 | 0.988350301 |
| 0.321321959 | 0.162321696 | 0.87105253 | 0.988350301 |
| 1.11014426 | 0.162321517 | 0.871052671 | 0.988350301 |
| 0.464262365 | -0.162310806 | 0.871061106 | 0.988350301 |
| 3.23342536 | 0.162302255 | 0.871067839 | 0.988350301 |
| 0.574552827 | 0.16230131 | 0.871068583 | 0.988350301 |
| 1.660532339 | -0.162293489 | 0.871074742 | 0.988350301 |
| 0.136069257 | -0.162277256 | 0.871087524 | 0.988350301 |
| 0.658307237 | -0.162257589 | 0.871103011 | 0.988350301 |
| 0.727666416 | 0.162226589 | 0.871127422 | 0.988350301 |
| 2.692078395 | 0.162213622 | 0.871137633 | 0.988350301 |
| 0.266359133 | -0.162198594 | 0.871149467 | 0.988350301 |
| 1.575799081 | 0.162141045 | 0.871194784 | 0.988350301 |
| 3.228026714 | -0.162138917 | 0.871196461 | 0.988350301 |
| 0.34345013 | -0.162135048 | 0.871199507 | 0.988350301 |
| 0.188505125 | 0.162124606 | 0.87120773 | 0.988350301 |
| 0.233234602 | -0.162044686 | 0.871270664 | 0.988350301 |
| 0.346873776 | -0.162036541 | 0.871277079 | 0.988350301 |
| 0.346184362 | -0.162030978 | 0.871281459 | 0.988350301 |
| 0.220013697 | 0.162010316 | 0.87129773 | 0.988350301 |
| 0.341261092 | 0.161987181 | 0.871315948 | 0.988350301 |
| 0.114192898 | -0.16197796 | 0.87132321 | 0.988350301 |
| 3.232532903 | -0.161971185 | 0.871328545 | 0.988350301 |
| 0.272539771 | 0.161970316 | 0.871329229 | 0.988350301 |
| 0.489621859 | 0.161944297 | 0.87134972 | 0.988350301 |
| 1.423084859 | -0.161897156 | 0.871386843 | 0.988350301 |
| 0.711734497 | -0.161888165 | 0.871393923 | 0.988350301 |
| 0.266555433 | -0.161832312 | 0.871437907 | 0.988350301 |
| 0.51043278 | -0.161830158 | 0.871439603 | 0.988350301 |
| 0.092443731 | 0.161806188 | 0.87145848 | 0.988350301 |
| 0.488430402 | 0.161805831 | 0.871458761 | 0.988350301 |
| 3.238337911 | 0.161802512 | 0.871461374 | 0.988350301 |
| 1.054423478 | -0.161723169 | 0.871523858 | 0.988350301 |
| 0.498685255 | -0.16170128 | 0.871541097 | 0.988350301 |
| 2.066087158 | 0.161682692 | 0.871555735 | 0.988350301 |
| 0.427038119 | -0.161669314 | 0.871566271 | 0.988350301 |
| 0.836237782 | 0.161587784 | 0.871630478 | 0.988350301 |
| 0.598895372 | 0.16157653 | 0.871639341 | 0.988350301 |
| 0.199916213 | 0.161564096 | 0.871649133 | 0.988350301 |
| 2.128671248 | -0.161519013 | 0.871684638 | 0.988350301 |
| 2.659434099 | 0.161513348 | 0.871689099 | 0.988350301 |
| 1.651862213 | 0.161487456 | 0.871709491 | 0.988350301 |

| | | | |
|---|---|---|---|
| 0.093283817 | -0.161478795 | 0.871716311 | 0.988350301 |
| 1.678158915 | -0.161440768 | 0.871746259 | 0.988356694 |
| 0.38080625 | 0.161362256 | 0.871808092 | 0.9883757 |
| 0.442745498 | -0.161321378 | 0.871840287 | 0.9883757 |
| 1.215534306 | -0.161317323 | 0.87184348 | 0.9883757 |
| 0.253536353 | -0.161296017 | 0.871860261 | 0.9883757 |
| 0.200445321 | -0.161190669 | 0.87194323 | 0.988416986 |
| 0.702567214 | -0.161172031 | 0.871957909 | 0.988416986 |
| 0.359724837 | 0.161157173 | 0.871969611 | 0.988416986 |
| 0.136184217 | 0.161122618 | 0.871996826 | 0.988420278 |
| 0.325623973 | 0.161028868 | 0.872070664 | 0.988441122 |
| 3.237645862 | -0.161021476 | 0.872076486 | 0.988441122 |
| 1.565661175 | 0.161006669 | 0.872088148 | 0.988441122 |
| 0.166570708 | -0.160940615 | 0.872140173 | 0.988444183 |
| 0.357931403 | 0.160924393 | 0.87215295 | 0.988444183 |
| 0.360575088 | -0.160894192 | 0.872176737 | 0.988444183 |
| 2.693036449 | -0.160848947 | 0.872212373 | 0.988444183 |
| 1.160989378 | -0.160848907 | 0.872212404 | 0.988444183 |
| 0.539054475 | 0.160813326 | 0.872240429 | 0.988448391 |
| 0.411400019 | -0.160714154 | 0.872318541 | 0.988509358 |
| 0.103239839 | 0.160555 | 0.8724439 | 0.988598278 |
| 0.147316176 | -0.160552791 | 0.87244564 | 0.988598278 |
| 2.109478998 | 0.160481329 | 0.872501928 | 0.988634507 |
| 3.239613323 | -0.160361335 | 0.872596446 | 0.988650495 |
| 0.202796334 | 0.160359111 | 0.872598197 | 0.988650495 |
| 0.27199237 | -0.160346903 | 0.872607814 | 0.988650495 |
| 2.130587769 | -0.16031315 | 0.872634401 | 0.988650495 |
| 0.162280464 | 0.160258187 | 0.872677695 | 0.988650495 |
| 0.800893712 | -0.160240792 | 0.872691397 | 0.988650495 |
| 2.691064958 | -0.160216137 | 0.872710818 | 0.988650495 |
| 0.143679594 | 0.160215827 | 0.872711062 | 0.988650495 |
| 0.112903139 | 0.160185585 | 0.872734884 | 0.988650495 |
| 0.276811724 | -0.159960149 | 0.872912467 | 0.988791871 |
| 0.06967493 | -0.159957406 | 0.872914627 | 0.988791871 |
| 3.233727743 | -0.159888204 | 0.87296914 | 0.988791871 |
| 0.09819215 | 0.15987763 | 0.872977471 | 0.988791871 |
| 1.375682485 | -0.159832659 | 0.873012897 | 0.988791871 |
| 2.68098132 | 0.159820126 | 0.873022769 | 0.988791871 |
| 3.22923285 | 0.159811046 | 0.873029923 | 0.988791871 |
| 0.445925551 | 0.159653708 | 0.873153869 | 0.988810182 |
| 1.174580741 | -0.159597145 | 0.873198428 | 0.988810182 |
| 0.282904006 | -0.159585337 | 0.873207731 | 0.988810182 |
| 0.332169157 | -0.159549767 | 0.873235752 | 0.988810182 |
| 0.453861898 | -0.159524254 | 0.873255851 | 0.988810182 |
| 2.086314304 | 0.159520517 | 0.873258795 | 0.988810182 |

| | | | |
| --- | --- | --- | --- |
| 0.127539755 | 0.159506551 | 0.873269798 | 0.988810182 |
| 1.101576765 | 0.159496392 | 0.873277801 | 0.988810182 |
| 2.138901263 | 0.159469019 | 0.873299365 | 0.988810182 |
| 1.329042985 | -0.159410287 | 0.873345634 | 0.988810182 |
| 1.141532704 | -0.159378551 | 0.873370637 | 0.988810182 |
| 0.388517428 | -0.159311496 | 0.873423464 | 0.988810182 |
| 2.70354453 | -0.15929975 | 0.873432718 | 0.988810182 |
| 0.297591265 | 0.159265913 | 0.873459375 | 0.988810182 |
| 0.669590557 | 0.159231263 | 0.873486674 | 0.988810182 |
| 2.036329036 | 0.1592302 | 0.873487511 | 0.988810182 |
| 2.721619816 | -0.159212529 | 0.873501433 | 0.988810182 |
| 0.263614258 | -0.159196761 | 0.873513856 | 0.988810182 |
| 2.127688164 | -0.159190793 | 0.873518557 | 0.988810182 |
| 2.097235538 | -0.159173105 | 0.873532493 | 0.988810182 |
| 2.751225591 | -0.159022903 | 0.87365083 | 0.98881654 |
| 0.506744202 | 0.159020961 | 0.873652359 | 0.98881654 |
| 1.314030005 | -0.158984615 | 0.873680995 | 0.98881654 |
| 0.401516566 | 0.15895483 | 0.873704462 | 0.98881654 |
| 0.640094527 | 0.158954083 | 0.873705051 | 0.98881654 |
| 3.235387093 | -0.158926982 | 0.873726403 | 0.98881654 |
| 2.128045127 | 0.15888867 | 0.873756587 | 0.98881654 |
| 2.739201131 | -0.158866292 | 0.873774218 | 0.98881654 |
| 0.132905561 | -0.158847017 | 0.873789405 | 0.98881654 |
| 1.084234702 | 0.158832504 | 0.873800839 | 0.98881654 |
| 2.717283282 | 0.158782275 | 0.873840414 | 0.98881654 |
| 1.776576362 | -0.158742845 | 0.873871481 | 0.98881654 |
| 0.418369676 | -0.158725089 | 0.873885471 | 0.98881654 |
| 1.626515298 | 0.158715314 | 0.873893173 | 0.98881654 |
| 2.713252161 | 0.158608562 | 0.873977283 | 0.98881654 |
| 0.206173835 | 0.158601824 | 0.873982592 | 0.98881654 |
| 0.172142334 | -0.158557851 | 0.874017239 | 0.98881654 |
| 0.111346322 | 0.158545699 | 0.874026813 | 0.98881654 |
| 0.470005681 | 0.158412849 | 0.87413149 | 0.98881654 |
| 2.760284319 | 0.158357605 | 0.874175019 | 0.98881654 |
| 0.149195608 | 0.158327757 | 0.874198537 | 0.98881654 |
| 0.182218084 | -0.158318418 | 0.874205895 | 0.98881654 |
| 2.705025505 | 0.158270636 | 0.874243546 | 0.98881654 |
| 2.109701282 | 0.15826828 | 0.874245402 | 0.98881654 |
| 0.243750571 | -0.158253493 | 0.874257054 | 0.98881654 |
| 3.228896924 | 0.158236148 | 0.874270721 | 0.98881654 |
| 0.498470501 | 0.158232822 | 0.874273341 | 0.98881654 |
| 0.58448224 | 0.158162479 | 0.874328769 | 0.98881654 |
| 0.525601727 | 0.158156759 | 0.874333276 | 0.98881654 |
| 0.150058942 | 0.158153511 | 0.874335835 | 0.98881654 |
| 1.130113064 | 0.158129245 | 0.874354956 | 0.98881654 |

| | | | |
|---|---|---|---|
| 0.543586643 | -0.158070973 | 0.874400873 | 0.98881654 |
| 0.233395584 | -0.157977716 | 0.874474358 | 0.98881654 |
| 0.191322792 | -0.15795901 | 0.874489099 | 0.98881654 |
| 1.157971863 | 0.157951817 | 0.874494766 | 0.98881654 |
| 0.219669529 | -0.157913741 | 0.87452477 | 0.98881654 |
| 3.233418635 | -0.157912421 | 0.87452581 | 0.98881654 |
| 1.037533692 | 0.157902354 | 0.874533743 | 0.98881654 |
| 0.487586429 | 0.157892443 | 0.874541553 | 0.98881654 |
| 3.236349968 | 0.157860311 | 0.874566873 | 0.98881654 |
| 2.689930645 | -0.157812217 | 0.874604771 | 0.98881654 |
| 0.432631889 | 0.157804129 | 0.874611145 | 0.98881654 |
| 0.191898574 | 0.157788023 | 0.874623837 | 0.98881654 |
| 1.197191131 | 0.157736104 | 0.87466475 | 0.98881654 |
| 1.760101435 | -0.157733486 | 0.874666813 | 0.98881654 |
| 0.507125563 | -0.157723279 | 0.874674856 | 0.98881654 |
| 1.187263616 | 0.157715271 | 0.874681167 | 0.98881654 |
| 0.113497322 | 0.157677272 | 0.874711111 | 0.988822898 |
| 0.681225422 | -0.157621489 | 0.874755069 | 0.988845097 |
| 0.204274082 | -0.15758731 | 0.874782004 | 0.988846392 |
| 0.099894662 | 0.15755831 | 0.874804857 | 0.988846392 |
| 2.661416506 | 0.157517633 | 0.874836912 | 0.988855134 |
| 0.286518608 | -0.157347045 | 0.874971346 | 0.988964588 |
| 0.232199171 | -0.157333026 | 0.874982393 | 0.988964588 |
| 1.101822914 | -0.157292599 | 0.875014253 | 0.988968767 |
| 1.229985587 | 0.157251198 | 0.87504688 | 0.988968767 |
| 0.369932333 | -0.157211198 | 0.875078404 | 0.988968767 |
| 1.974473532 | -0.157191195 | 0.875094167 | 0.988968767 |
| 0.772535221 | 0.157174009 | 0.875107711 | 0.988968767 |
| 2.671890536 | -0.157115835 | 0.875153558 | 0.98899309 |
| 2.134610788 | 0.157044401 | 0.875209856 | 0.989016257 |
| 0.098571523 | -0.157024868 | 0.875225249 | 0.989016257 |
| 2.096044481 | -0.156978236 | 0.875262 | 0.989016257 |
| 0.608980457 | 0.156966361 | 0.87527136 | 0.989016257 |
| 0.086026164 | -0.156924343 | 0.875304475 | 0.989021245 |
| 0.564864049 | -0.156817454 | 0.875388717 | 0.989021245 |
| 1.628071244 | 0.156816025 | 0.875389843 | 0.989021245 |
| 0.445458164 | 0.156699546 | 0.875481645 | 0.989021245 |
| 0.185096872 | -0.156638411 | 0.875529828 | 0.989021245 |
| 2.152757251 | -0.156635659 | 0.875531997 | 0.989021245 |
| 1.617318774 | 0.156615074 | 0.875548222 | 0.989021245 |
| 0.135801956 | 0.156588258 | 0.875569357 | 0.989021245 |
| 0.177527029 | 0.156504889 | 0.875635066 | 0.989021245 |
| 1.108494265 | -0.156482781 | 0.875652491 | 0.989021245 |
| 0.213662124 | -0.156472672 | 0.875660459 | 0.989021245 |
| 0.112399484 | -0.156368844 | 0.875742294 | 0.989021245 |

| | | | |
|---|---|---|---|
| 3.239083614 | -0.156358356 | 0.875750561 | 0.989021245 |
| 1.238667544 | -0.156313871 | 0.875785623 | 0.989021245 |
| 1.646043627 | -0.156291103 | 0.875803569 | 0.989021245 |
| 0.641106656 | -0.156269126 | 0.875820891 | 0.989021245 |
| 1.571609559 | 0.156263582 | 0.875825261 | 0.989021245 |
| 0.536494783 | -0.156207795 | 0.875869232 | 0.989021245 |
| 0.464276954 | -0.156168673 | 0.875900069 | 0.989021245 |
| 0.228682594 | 0.156152736 | 0.875912631 | 0.989021245 |
| 2.130833038 | 0.156136386 | 0.875925518 | 0.989021245 |
| 0.060916495 | -0.156133595 | 0.875927718 | 0.989021245 |
| 0.504831968 | -0.156112861 | 0.875944061 | 0.989021245 |
| 0.505422889 | -0.156110811 | 0.875945677 | 0.989021245 |
| 0.647796909 | -0.15609107 | 0.875961237 | 0.989021245 |
| 1.599354363 | -0.156067007 | 0.875980204 | 0.989021245 |
| 0.384598966 | 0.156061489 | 0.875984553 | 0.989021245 |
| 1.149551502 | -0.156031845 | 0.87600792 | 0.989021245 |
| 3.229229996 | -0.155998561 | 0.876034155 | 0.989021245 |
| 3.240135691 | 0.155997931 | 0.876034652 | 0.989021245 |
| 0.425117461 | 0.155954884 | 0.876068583 | 0.989021245 |
| 0.187675347 | -0.155881417 | 0.876126494 | 0.989021245 |
| 0.532843791 | -0.155866575 | 0.876138193 | 0.989021245 |
| 1.593690209 | -0.155855891 | 0.876146614 | 0.989021245 |
| 1.581350426 | -0.155833568 | 0.87616421 | 0.989021245 |
| 2.59897909 | 0.155749347 | 0.876230599 | 0.989021245 |
| 0.185246447 | -0.15573568 | 0.876241372 | 0.989021245 |
| 1.197153062 | -0.155710366 | 0.876261326 | 0.989021245 |
| 0.226332657 | -0.155686326 | 0.876280276 | 0.989021245 |
| 2.154623584 | -0.155660046 | 0.876300992 | 0.989021245 |
| 0.069096891 | 0.155648345 | 0.876310216 | 0.989021245 |
| 0.386475398 | -0.155629192 | 0.876325313 | 0.989021245 |
| 0.10053491 | 0.155607992 | 0.876342025 | 0.989021245 |
| 0.456456688 | 0.155602834 | 0.876346091 | 0.989021245 |
| 0.469354682 | -0.155527323 | 0.876405616 | 0.98902418 |
| 0.677522619 | -0.155507207 | 0.876421473 | 0.98902418 |
| 1.094943303 | -0.155488359 | 0.87643633 | 0.98902418 |
| 1.238142875 | -0.155464152 | 0.876455413 | 0.98902418 |
| 0.752261761 | 0.155445243 | 0.876470319 | 0.98902418 |
| 2.785346307 | -0.155239667 | 0.876632377 | 0.989041283 |
| 0.204983814 | 0.1552146 | 0.876652139 | 0.989041283 |
| 0.315176076 | -0.155213201 | 0.876653242 | 0.989041283 |
| 1.255436633 | -0.155195401 | 0.876667274 | 0.989041283 |
| 0.262983411 | -0.155153363 | 0.876700414 | 0.989041283 |
| 2.709616395 | -0.155140632 | 0.876710451 | 0.989041283 |
| 0.438486157 | 0.155114483 | 0.876731064 | 0.989041283 |
| 0.242621339 | 0.155110872 | 0.876733912 | 0.989041283 |

| | | | |
|---|---|---|---|
| 2.661403862 | 0.155092679 | 0.876748253 | 0.989041283 |
| 0.545292966 | -0.155050957 | 0.876781145 | 0.989041283 |
| 0.166488115 | -0.155011399 | 0.876812331 | 0.989041283 |
| 0.25380328 | -0.15499638 | 0.876824171 | 0.989041283 |
| 2.138150289 | 0.154960916 | 0.876852129 | 0.989041283 |
| 0.204383916 | -0.15492728 | 0.876878647 | 0.989041283 |
| 0.15925435 | -0.154909262 | 0.876892852 | 0.989041283 |
| 0.697825978 | 0.154889729 | 0.876908251 | 0.989041283 |
| 2.661775902 | -0.15486549 | 0.87692736 | 0.989041283 |
| 0.738163685 | 0.154752403 | 0.877016516 | 0.989041283 |
| 0.738163685 | 0.154752403 | 0.877016516 | 0.989041283 |
| 0.738163685 | 0.154752403 | 0.877016516 | 0.989041283 |
| 0.738163685 | 0.154752403 | 0.877016516 | 0.989041283 |
| 1.109171312 | -0.154689367 | 0.877066213 | 0.989041283 |
| 0.088175994 | 0.15466596 | 0.877084667 | 0.989041283 |
| 0.352467807 | -0.154664567 | 0.877085765 | 0.989041283 |
| 0.181061836 | -0.154654601 | 0.877093623 | 0.989041283 |
| 1.552002405 | -0.15456815 | 0.877161781 | 0.989069756 |
| 0.43186348 | 0.154560864 | 0.877167525 | 0.989069756 |
| 1.590137853 | -0.154504614 | 0.877211874 | 0.989092331 |
| 0.431891268 | 0.154470919 | 0.877238439 | 0.989094855 |
| 0.331816732 | -0.154391672 | 0.877300919 | 0.989137871 |
| 1.646534658 | -0.154276439 | 0.877391774 | 0.989161789 |
| 0.222172796 | 0.154228181 | 0.877429823 | 0.989161789 |
| 0.735519041 | 0.154225045 | 0.877432295 | 0.989161789 |
| 0.097486962 | 0.154213578 | 0.877441337 | 0.989161789 |
| 0.119030292 | -0.154210483 | 0.877443776 | 0.989161789 |
| 0.344718668 | -0.15416639 | 0.877478542 | 0.989173554 |
| 0.273911577 | -0.154123546 | 0.877512323 | 0.989184208 |
| 0.525832697 | -0.153952459 | 0.87764722 | 0.989308844 |
| 0.682229409 | 0.15391392 | 0.877677608 | 0.98931567 |
| 0.404536312 | -0.15380807 | 0.877761071 | 0.989327861 |
| 3.229586854 | 0.153760801 | 0.877798343 | 0.989327861 |
| 3.229586854 | 0.153760801 | 0.877798343 | 0.989327861 |
| 3.23294794 | 0.153700203 | 0.877846125 | 0.989327861 |
| 0.319955633 | 0.153686071 | 0.877857268 | 0.989327861 |
| 1.26738058 | 0.153666167 | 0.877872963 | 0.989327861 |
| 0.138357647 | -0.153619336 | 0.87790989 | 0.989327861 |
| 0.257068377 | -0.153613354 | 0.877914607 | 0.989327861 |
| 0.456809509 | 0.153579911 | 0.877940978 | 0.989327861 |
| 0.471183401 | -0.153573774 | 0.877945817 | 0.989327861 |
| 0.424347333 | 0.153551082 | 0.877963711 | 0.989327861 |
| 0.127649654 | 0.153529892 | 0.877980419 | 0.989327861 |
| 0.363291064 | -0.153356082 | 0.878117477 | 0.989448858 |
| 0.185550182 | -0.153315878 | 0.87814918 | 0.989448858 |

| | | | |
|---|---|---|---|
| 1.191201735 | -0.153301135 | 0.878160805 | 0.989448858 |
| 2.19426707 | -0.153260706 | 0.878192686 | 0.989457359 |
| 1.117778486 | 0.153201281 | 0.878239548 | 0.9894729 |
| 3.237261782 | 0.153181491 | 0.878255154 | 0.9894729 |
| 0.187445322 | 0.153145967 | 0.878283167 | 0.989477043 |
| 1.657022504 | -0.153100565 | 0.87831897 | 0.989489961 |
| 2.044003145 | 0.153012456 | 0.878388452 | 0.989540819 |
| 0.331225625 | 0.152974489 | 0.878418393 | 0.989543637 |
| 1.184737381 | 0.152932083 | 0.878451835 | 0.989543637 |
| 2.132566693 | 0.152916697 | 0.878463969 | 0.989543637 |
| 0.617446852 | 0.152821908 | 0.87853872 | 0.989600424 |
| 1.143358932 | -0.152554665 | 0.878749478 | 0.989658918 |
| 2.162742797 | 0.152523628 | 0.878773956 | 0.989658918 |
| 0.157622377 | 0.152483928 | 0.878805266 | 0.989658918 |
| 1.656406477 | 0.152315429 | 0.878938156 | 0.989658918 |
| 0.445722285 | -0.152293868 | 0.878955161 | 0.989658918 |
| 1.577508677 | 0.152264312 | 0.878978471 | 0.989658918 |
| 1.587149267 | 0.152227795 | 0.879007272 | 0.989658918 |
| 0.354651212 | -0.152165372 | 0.879056505 | 0.989658918 |
| 1.655363251 | -0.152160005 | 0.879060738 | 0.989658918 |
| 0.381966541 | -0.152131668 | 0.879083088 | 0.989658918 |
| 2.198110172 | 0.152084909 | 0.879119967 | 0.989658918 |
| 0.436370572 | -0.152038453 | 0.879156607 | 0.989658918 |
| 0.777824269 | -0.151988785 | 0.879195781 | 0.989658918 |
| 1.228156513 | 0.151974107 | 0.879207358 | 0.989658918 |
| 0.332541103 | -0.151957629 | 0.879220354 | 0.989658918 |
| 2.720475665 | -0.151954517 | 0.879222809 | 0.989658918 |
| 0.543259716 | -0.15189007 | 0.87927364 | 0.989658918 |
| 0.525520045 | -0.151848395 | 0.879306511 | 0.989658918 |
| 0.297202881 | -0.151842376 | 0.879311258 | 0.989658918 |
| 0.195752165 | -0.151809511 | 0.879337181 | 0.989658918 |
| 0.139633592 | 0.151792619 | 0.879350504 | 0.989658918 |
| 0.412545479 | -0.151698885 | 0.879424437 | 0.989658918 |
| 0.126922598 | -0.151691608 | 0.879430176 | 0.989658918 |
| 0.223437149 | 0.151679892 | 0.879439417 | 0.989658918 |
| 0.265028296 | 0.151650903 | 0.879462283 | 0.989658918 |
| 1.585460888 | -0.151619925 | 0.879486717 | 0.989658918 |
| 0.475471999 | 0.151459885 | 0.879612953 | 0.989658918 |
| 1.623485567 | 0.151378878 | 0.87967685 | 0.989658918 |
| 0.1142761 | -0.151363664 | 0.879688851 | 0.989658918 |
| 1.667163926 | -0.151352517 | 0.879697644 | 0.989658918 |
| 0.192652859 | 0.151347904 | 0.879701282 | 0.989658918 |
| 2.069764697 | -0.151314154 | 0.879727905 | 0.989658918 |
| 0.284403062 | -0.151312962 | 0.879728845 | 0.989658918 |
| 0.171222882 | -0.151254224 | 0.879775178 | 0.989658918 |

| | | | |
| --- | --- | --- | --- |
| 0.813373825 | 0.15121029 | 0.879809834 | 0.989658918 |
| 1.553912846 | 0.151192894 | 0.879823556 | 0.989658918 |
| 1.576112424 | -0.151168428 | 0.879842855 | 0.989658918 |
| 0.572023461 | 0.151162624 | 0.879847433 | 0.989658918 |
| 2.870067327 | -0.151142458 | 0.87986334 | 0.989658918 |
| 3.241581055 | 0.151119852 | 0.879881173 | 0.989658918 |
| 2.689498283 | 0.151105193 | 0.879892736 | 0.989658918 |
| 0.917891338 | -0.151099999 | 0.879896833 | 0.989658918 |
| 0.476408023 | 0.151059929 | 0.879928441 | 0.989658918 |
| 1.641565129 | 0.151043995 | 0.879941011 | 0.989658918 |
| 2.689754585 | -0.151041716 | 0.879942809 | 0.989658918 |
| 2.111196979 | 0.15099356 | 0.879980796 | 0.989658918 |
| 0.463331295 | 0.150941094 | 0.880022184 | 0.989658918 |
| 0.264627346 | 0.150889167 | 0.880063146 | 0.989658918 |
| 1.123958112 | -0.150818687 | 0.880118745 | 0.989658918 |
| 2.105575261 | -0.150734984 | 0.880184775 | 0.989658918 |
| 0.093658957 | 0.150731815 | 0.880187275 | 0.989658918 |
| 0.257403184 | -0.150722332 | 0.880194756 | 0.989658918 |
| 0.573409938 | -0.150710872 | 0.880203796 | 0.989658918 |
| 1.601591345 | -0.150701616 | 0.880211099 | 0.989658918 |
| 0.2748371 | 0.150684277 | 0.880224777 | 0.989658918 |
| 3.236625923 | 0.150674336 | 0.880232619 | 0.989658918 |
| 0.214571195 | -0.150665198 | 0.880239828 | 0.989658918 |
| 0.44930196 | -0.150579569 | 0.880307379 | 0.989658918 |
| 0.62254421 | 0.150399127 | 0.88044973 | 0.989658918 |
| 0.278146026 | -0.15039074 | 0.880456347 | 0.989658918 |
| 0.099737953 | 0.150363608 | 0.880477751 | 0.989658918 |
| 0.395594896 | 0.150342424 | 0.880494464 | 0.989658918 |
| 2.119511224 | 0.150268984 | 0.880552402 | 0.989658918 |
| 0.099652726 | -0.150265348 | 0.880555271 | 0.989658918 |
| 0.472018744 | 0.150242634 | 0.880573191 | 0.989658918 |
| 0.566087331 | -0.15022243 | 0.88058913 | 0.989658918 |
| 2.686554432 | -0.150221048 | 0.88059022 | 0.989658918 |
| 0.563184597 | 0.15018999 | 0.880614723 | 0.989658918 |
| 1.691665717 | 0.150172754 | 0.880628321 | 0.989658918 |
| 0.247574234 | -0.150160478 | 0.880638007 | 0.989658918 |
| 0.402618266 | -0.150155065 | 0.880642277 | 0.989658918 |
| 2.668859281 | 0.150150085 | 0.880646206 | 0.989658918 |
| 1.706190932 | -0.150129979 | 0.880662069 | 0.989658918 |
| 0.529898956 | 0.150086875 | 0.880696075 | 0.989658918 |
| 2.695846951 | -0.150063146 | 0.880714796 | 0.989658918 |
| 0.198778173 | 0.1500093 | 0.880757278 | 0.989658918 |
| 0.555184889 | 0.149956561 | 0.880798887 | 0.989658918 |
| 0.131906517 | 0.149884008 | 0.880856129 | 0.989658918 |
| 0.682202145 | 0.149859197 | 0.880875704 | 0.989658918 |

| | | | |
|---|---|---|---|
| 1.252058449 | 0.149853844 | 0.880879928 | 0.989658918 |
| 1.325612059 | 0.149841727 | 0.880889487 | 0.989658918 |
| 1.637120949 | 0.149751783 | 0.880960452 | 0.989658918 |
| 0.504915207 | -0.149715625 | 0.88098898 | 0.989658918 |
| 0.5128815 | 0.149706222 | 0.880996399 | 0.989658918 |
| 0.388841732 | 0.149674991 | 0.88102104 | 0.989658918 |
| 0.281365278 | -0.149654964 | 0.881036842 | 0.989658918 |
| 1.312419355 | -0.149653393 | 0.881038081 | 0.989658918 |
| 0.23315103 | -0.149626795 | 0.881059067 | 0.989658918 |
| 2.682179527 | -0.149582912 | 0.881093691 | 0.989658918 |
| 0.178973475 | -0.149581064 | 0.881095149 | 0.989658918 |
| 0.498319645 | -0.149548136 | 0.881121129 | 0.989658918 |
| 1.15603732 | 0.149541921 | 0.881126033 | 0.989658918 |
| 0.669390817 | -0.149541837 | 0.881126099 | 0.989658918 |
| 0.277897692 | -0.149530702 | 0.881134885 | 0.989658918 |
| 1.108254329 | -0.149525456 | 0.881139024 | 0.989658918 |
| 0.766683631 | 0.149513061 | 0.881148804 | 0.989658918 |
| 1.274338313 | 0.149502201 | 0.881157373 | 0.989658918 |
| 0.436031075 | -0.14939969 | 0.881238256 | 0.989658918 |
| 0.35132007 | 0.149397908 | 0.881239662 | 0.989658918 |
| 0.626824141 | 0.149377976 | 0.881255389 | 0.989658918 |
| 0.603952822 | 0.149310536 | 0.881308602 | 0.989658918 |
| 0.154861276 | -0.149301849 | 0.881315456 | 0.989658918 |
| 2.686966015 | -0.149200543 | 0.881395391 | 0.989658918 |
| 0.467982224 | 0.149184416 | 0.881408117 | 0.989658918 |
| 0.324954264 | -0.149147987 | 0.881436861 | 0.989658918 |
| 0.165726147 | 0.149147087 | 0.881437572 | 0.989658918 |
| 2.720222661 | -0.149119058 | 0.881459688 | 0.989658918 |
| 0.6544626 | 0.148991832 | 0.881560078 | 0.989658918 |
| 0.544947944 | 0.148981623 | 0.881568134 | 0.989658918 |
| 1.265061024 | -0.148971449 | 0.881576162 | 0.989658918 |
| 3.232089033 | -0.148909779 | 0.881624824 | 0.989658918 |
| 0.382668126 | 0.14888474 | 0.881644583 | 0.989658918 |
| 1.566916115 | 0.148825281 | 0.881691501 | 0.989658918 |
| 1.211872523 | -0.148818109 | 0.881697161 | 0.989658918 |
| 0.589898483 | -0.148770517 | 0.881734716 | 0.989658918 |
| 0.106624573 | 0.148751559 | 0.881749675 | 0.989658918 |
| 1.222270935 | -0.148741999 | 0.881757219 | 0.989658918 |
| 0.12639018 | -0.148715406 | 0.881778204 | 0.989658918 |
| 0.275915225 | -0.148662112 | 0.881820259 | 0.989658918 |
| 3.23053766 | 0.148650348 | 0.881829542 | 0.989658918 |
| 0.114928867 | 0.148618685 | 0.881854528 | 0.989658918 |
| 1.624010475 | -0.14859569 | 0.881872674 | 0.989658918 |
| 0.729362081 | -0.148548508 | 0.881909906 | 0.989658918 |
| 0.646974129 | -0.148546346 | 0.881911613 | 0.989658918 |

| | | | |
|---|---|---|---|
| 2.08779121 | -0.148478189 | 0.881965398 | 0.989658918 |
| 2.71964027 | 0.148458138 | 0.881981221 | 0.989658918 |
| 1.350612117 | 0.148445297 | 0.881991354 | 0.989658918 |
| 3.233542672 | -0.148426596 | 0.882006112 | 0.989658918 |
| 0.237074354 | -0.148355765 | 0.882062008 | 0.989658918 |
| 0.139319782 | 0.148337075 | 0.882076757 | 0.989658918 |
| 0.398419406 | 0.148295275 | 0.882109744 | 0.989658918 |
| 1.028980351 | 0.148289568 | 0.882114248 | 0.989658918 |
| 0.28949766 | -0.14826891 | 0.882130551 | 0.989658918 |
| 1.094681714 | -0.148200323 | 0.882184677 | 0.989658918 |
| 1.092626298 | 0.14818808 | 0.882194339 | 0.989658918 |
| 3.228132879 | 0.148174851 | 0.882204779 | 0.989658918 |
| 0.636667865 | 0.14816871 | 0.882209625 | 0.989658918 |
| 0.711259946 | -0.148082205 | 0.882277893 | 0.989658918 |
| 0.803533822 | -0.148053286 | 0.882300716 | 0.989658918 |
| 1.149014384 | -0.148049735 | 0.882303518 | 0.989658918 |
| 2.701202852 | -0.148044738 | 0.882307461 | 0.989658918 |
| 0.073105509 | -0.148043962 | 0.882308074 | 0.989658918 |
| 0.421587141 | 0.148039201 | 0.882311831 | 0.989658918 |
| 2.102553275 | -0.148036208 | 0.882314193 | 0.989658918 |
| 0.363365811 | 0.148020087 | 0.882326916 | 0.989658918 |
| 1.680089614 | 0.148014963 | 0.88233096 | 0.989658918 |
| 0.134844876 | 0.147989294 | 0.882351217 | 0.989658918 |
| 1.515284931 | -0.147985714 | 0.882354043 | 0.989658918 |
| 1.515284931 | -0.147985714 | 0.882354043 | 0.989658918 |
| 0.327147159 | 0.147952413 | 0.882380323 | 0.989658918 |
| 3.227906762 | 0.147918391 | 0.882407174 | 0.989658918 |
| 2.12792917 | -0.147917282 | 0.88240805 | 0.989658918 |
| 0.480990794 | 0.147834501 | 0.882473381 | 0.989658918 |
| 1.715850427 | -0.147829635 | 0.882477221 | 0.989658918 |
| 0.133261888 | 0.147823403 | 0.88248214 | 0.989658918 |
| 0.487568504 | 0.147818071 | 0.882486347 | 0.989658918 |
| 0.101626216 | 0.147813789 | 0.882489727 | 0.989658918 |
| 0.427015459 | 0.14780895 | 0.882493546 | 0.989658918 |
| 2.240768468 | 0.147744512 | 0.882544401 | 0.989658918 |
| 0.240060132 | 0.147738894 | 0.882548835 | 0.989658918 |
| 1.616969014 | -0.147656664 | 0.882613734 | 0.989658918 |
| 0.513733746 | 0.147654887 | 0.882615137 | 0.989658918 |
| 0.311562515 | 0.147654237 | 0.882615649 | 0.989658918 |
| 0.311281323 | -0.147642802 | 0.882624674 | 0.989658918 |
| 0.378733364 | 0.147630668 | 0.882634251 | 0.989658918 |
| 1.024608772 | 0.147594094 | 0.882663116 | 0.989658918 |
| 1.575339794 | 0.14744789 | 0.882778508 | 0.989658918 |
| 0.467514196 | -0.147391252 | 0.88282321 | 0.989658918 |
| 0.195198289 | 0.147329413 | 0.882872017 | 0.989658918 |

| | | | |
|---|---|---|---|
| 0.619061588 | 0.147319151 | 0.882880117 | 0.989658918 |
| 0.332881995 | -0.147293887 | 0.882900057 | 0.989658918 |
| 1.066637392 | -0.147288356 | 0.882904423 | 0.989658918 |
| 2.75268668 | -0.147260872 | 0.882926115 | 0.989658918 |
| 0.202543931 | -0.147247254 | 0.882936863 | 0.989658918 |
| 0.385981185 | -0.147241799 | 0.882941169 | 0.989658918 |
| 0.218780756 | -0.147239257 | 0.882943176 | 0.989658918 |
| 1.552002348 | -0.147215975 | 0.882961551 | 0.989658918 |
| 0.17564836 | -0.147208691 | 0.882967301 | 0.989658918 |
| 0.235042298 | -0.14720825 | 0.882967649 | 0.989658918 |
| 1.136637825 | 0.147202685 | 0.882972041 | 0.989658918 |
| 0.341153326 | -0.147083293 | 0.883066276 | 0.989728841 |
| 0.419811645 | -0.147008492 | 0.883125317 | 0.989728841 |
| 0.582857964 | 0.147001265 | 0.883131022 | 0.989728841 |
| 1.10389568 | -0.146969441 | 0.883156141 | 0.989728841 |
| 1.10389568 | -0.146969441 | 0.883156141 | 0.989728841 |
| 0.541892956 | -0.146781091 | 0.88330481 | 0.989868167 |
| 0.206831338 | 0.146743268 | 0.883334665 | 0.98987434 |
| 0.210273462 | -0.146699271 | 0.883369394 | 0.989885975 |
| 1.043994833 | 0.146633415 | 0.883421377 | 0.989908717 |
| 1.189591267 | 0.14661187 | 0.883438384 | 0.989908717 |
| 0.140462405 | -0.146510209 | 0.883518631 | 0.989952184 |
| 0.253235968 | 0.146449539 | 0.883566522 | 0.989952184 |
| 0.747590033 | 0.146432742 | 0.883579781 | 0.989952184 |
| 1.107003032 | -0.146389207 | 0.883614147 | 0.989952184 |
| 2.070373453 | -0.146386336 | 0.883616414 | 0.989952184 |
| 0.29677677 | 0.146356964 | 0.883639599 | 0.989952184 |
| 0.667869304 | 0.146260149 | 0.883716024 | 0.989952184 |
| 0.215007341 | -0.146231664 | 0.88373851 | 0.989952184 |
| 1.329579984 | 0.146213939 | 0.883752502 | 0.989952184 |
| 2.052159047 | 0.14619575 | 0.883766861 | 0.989952184 |
| 2.676264236 | -0.146189063 | 0.88377214 | 0.989952184 |
| 2.654538986 | 0.146133484 | 0.883816014 | 0.989952184 |
| 1.196545035 | 0.146109173 | 0.883835205 | 0.989952184 |
| 0.255023945 | 0.146105716 | 0.883837934 | 0.989952184 |
| 0.467986695 | -0.146092919 | 0.883848036 | 0.989952184 |
| 0.706818464 | 0.14606514 | 0.883869965 | 0.989952184 |
| 0.335074533 | 0.146032352 | 0.883895849 | 0.989952184 |
| 3.23711632 | 0.14600753 | 0.883915444 | 0.989952184 |
| 0.402678693 | 0.145945012 | 0.883964798 | 0.989961043 |
| 0.986724478 | -0.145935824 | 0.883972051 | 0.989961043 |
| 3.228336934 | -0.145812088 | 0.884069733 | 0.990043167 |
| 0.237149145 | -0.145770105 | 0.884102877 | 0.990053013 |
| 0.281238314 | -0.145563899 | 0.884265669 | 0.990187566 |
| 0.073345702 | 0.145476994 | 0.884334279 | 0.990187566 |

| | | | |
|---|---|---|---|
| 0.279570368 | -0.145475644 | 0.884335344 | 0.990187566 |
| 2.660185819 | -0.145468002 | 0.884341377 | 0.990187566 |
| 0.323411974 | 0.14546191 | 0.884346187 | 0.990187566 |
| 0.203925491 | 0.145377995 | 0.884412438 | 0.990187566 |
| 1.654759924 | -0.145307128 | 0.884468387 | 0.990187566 |
| 1.654759924 | -0.145307128 | 0.884468387 | 0.990187566 |
| 0.227356303 | -0.145229792 | 0.884529445 | 0.990187566 |
| 0.333669114 | -0.145227604 | 0.884531172 | 0.990187566 |
| 0.586667281 | -0.14518327 | 0.884566175 | 0.990187566 |
| 0.302639908 | 0.145174863 | 0.884572812 | 0.990187566 |
| 0.429182045 | -0.145171629 | 0.884575365 | 0.990187566 |
| 0.337575022 | 0.145156857 | 0.884587028 | 0.990187566 |
| 0.707035419 | 0.145126491 | 0.884611003 | 0.990187566 |
| 1.596591323 | -0.145124348 | 0.884612695 | 0.990187566 |
| 1.709431361 | -0.14503149 | 0.884686009 | 0.990198373 |
| 3.232056363 | 0.145013856 | 0.884699932 | 0.990198373 |
| 0.541235564 | 0.145013416 | 0.88470028 | 0.990198373 |
| 0.837262769 | -0.144988734 | 0.884719767 | 0.990198373 |
| 2.715925927 | 0.144905782 | 0.884785261 | 0.9902184 |
| 0.180121209 | -0.144865498 | 0.884817067 | 0.9902184 |
| 0.285083089 | -0.144861662 | 0.884820096 | 0.9902184 |
| 1.084969175 | 0.144842685 | 0.88483508 | 0.9902184 |
| 0.345923073 | 0.144794949 | 0.88487277 | 0.99021945 |
| 0.351800572 | 0.144779805 | 0.884884728 | 0.99021945 |
| 0.317859118 | -0.144684584 | 0.884959911 | 0.99022149 |
| 0.440661138 | -0.144682223 | 0.884961776 | 0.99022149 |
| 2.121426039 | -0.144576026 | 0.885045626 | 0.99022149 |
| 0.54186118 | 0.144552649 | 0.885064085 | 0.99022149 |
| 0.394305114 | -0.144537158 | 0.885076316 | 0.99022149 |
| 0.436198528 | 0.144536188 | 0.885077083 | 0.99022149 |
| 2.072972086 | -0.144536024 | 0.885077212 | 0.99022149 |
| 2.77491931 | -0.144506122 | 0.885100822 | 0.99022149 |
| 1.127522932 | -0.144499887 | 0.885105746 | 0.99022149 |
| 0.465575953 | 0.144431932 | 0.885159403 | 0.990231752 |
| 1.170094561 | 0.144396096 | 0.8851877 | 0.990231752 |
| 0.150217229 | 0.144299373 | 0.885264073 | 0.990231752 |
| 0.729090455 | -0.144296283 | 0.885266513 | 0.990231752 |
| 0.581382275 | 0.144286439 | 0.885274286 | 0.990231752 |
| 0.515666477 | 0.14426941 | 0.885287733 | 0.990231752 |
| 0.515666477 | 0.14426941 | 0.885287733 | 0.990231752 |
| 0.222445666 | -0.144241515 | 0.885309759 | 0.990231752 |
| 1.318292489 | 0.144192414 | 0.885348531 | 0.99023796 |
| 3.232005941 | 0.144088101 | 0.885430901 | 0.99023796 |
| 3.22862924 | -0.143997517 | 0.88550243 | 0.99023796 |
| 0.629865926 | -0.143989456 | 0.885508795 | 0.99023796 |

| | | | |
|---|---|---|---|
| 0.136586685 | -0.143948744 | 0.885540944 | 0.99023796 |
| 1.626855911 | -0.143917368 | 0.885565721 | 0.99023796 |
| 0.78350097 | -0.143879549 | 0.885595585 | 0.99023796 |
| 1.247757968 | 0.143850706 | 0.885618362 | 0.99023796 |
| 0.774579515 | 0.143833651 | 0.885631829 | 0.99023796 |
| 0.109241399 | -0.143807022 | 0.885652858 | 0.99023796 |
| 0.193452781 | -0.143788124 | 0.885667781 | 0.99023796 |
| 2.729589768 | 0.143719565 | 0.885721921 | 0.99023796 |
| 1.563777512 | -0.143714712 | 0.885725754 | 0.99023796 |
| 2.10084923 | -0.143712613 | 0.885727411 | 0.99023796 |
| 1.15468176 | 0.143704434 | 0.88573387 | 0.99023796 |
| 1.611108684 | 0.143698052 | 0.88573891 | 0.99023796 |
| 0.135026859 | -0.143676944 | 0.885755578 | 0.99023796 |
| 0.533316765 | 0.143657998 | 0.88577054 | 0.99023796 |
| 1.554193534 | -0.143633646 | 0.885789771 | 0.99023796 |
| 1.148404554 | 0.143579596 | 0.885832453 | 0.99023796 |
| 0.582966977 | -0.14354784 | 0.885857532 | 0.99023796 |
| 0.656893074 | 0.143535619 | 0.885867182 | 0.99023796 |
| 0.509787765 | -0.143525111 | 0.885875481 | 0.99023796 |
| 0.259194235 | 0.143467572 | 0.88592092 | 0.990250043 |
| 1.611353718 | 0.143449741 | 0.885935002 | 0.990250043 |
| 0.340190607 | -0.143389377 | 0.885982672 | 0.990276102 |
| 0.626664973 | 0.143346405 | 0.886016609 | 0.990283569 |
| 0.48251842 | -0.143308649 | 0.886046426 | 0.990283569 |
| 2.665163249 | -0.143288393 | 0.886062422 | 0.990283569 |
| 0.084075204 | 0.143205542 | 0.886127853 | 0.990323872 |
| 2.15836097 | 0.143181047 | 0.886147198 | 0.990323872 |
| 0.100225375 | -0.143082668 | 0.886224893 | 0.990324517 |
| 1.688341266 | 0.143076383 | 0.886229857 | 0.990324517 |
| 0.509644995 | -0.143036058 | 0.886261704 | 0.990324517 |
| 0.684676022 | -0.142989051 | 0.886298829 | 0.990324517 |
| 1.618873465 | 0.142954287 | 0.886326284 | 0.990324517 |
| 2.185225588 | -0.142901914 | 0.886367647 | 0.990324517 |
| 0.170398751 | 0.142859334 | 0.886401276 | 0.990324517 |
| 1.021107904 | 0.142834383 | 0.886420982 | 0.990324517 |
| 0.305217526 | -0.142785149 | 0.886459866 | 0.990324517 |
| 0.22736874 | 0.142698879 | 0.886528002 | 0.990324517 |
| 0.183034757 | 0.142694264 | 0.886531647 | 0.990324517 |
| 1.230956551 | 0.142674814 | 0.886547009 | 0.990324517 |
| 2.762313812 | -0.142657734 | 0.886560499 | 0.990324517 |
| 1.545217956 | -0.142644792 | 0.886570721 | 0.990324517 |
| 0.760680157 | 0.142605906 | 0.886601433 | 0.990324517 |
| 0.410797339 | -0.142597722 | 0.886607897 | 0.990324517 |
| 0.833591252 | 0.142592051 | 0.886612376 | 0.990324517 |
| 2.133346323 | -0.14253758 | 0.886655398 | 0.990324517 |

| | | | |
| --- | --- | --- | --- |
| 0.633861176 | -0.142454017 | 0.886721398 | 0.990324517 |
| 1.585869415 | -0.142427604 | 0.88674226 | 0.990324517 |
| 0.150219811 | -0.142374748 | 0.886784007 | 0.990324517 |
| 0.233767243 | -0.142336773 | 0.886814002 | 0.990324517 |
| 0.557777581 | -0.142327483 | 0.886821339 | 0.990324517 |
| 2.723570366 | -0.142298106 | 0.886844543 | 0.990324517 |
| 3.230155272 | -0.142282694 | 0.886856715 | 0.990324517 |
| 0.205834778 | -0.142263846 | 0.886871602 | 0.990324517 |
| 0.213244124 | -0.14216573 | 0.8869491 | 0.990324517 |
| 2.075287158 | 0.142068696 | 0.887025744 | 0.990324517 |
| 0.17324524 | -0.142025367 | 0.887059969 | 0.990324517 |
| 1.1563202 | 0.142012044 | 0.887070492 | 0.990324517 |
| 2.108580315 | 0.142011375 | 0.887071021 | 0.990324517 |
| 2.754938833 | -0.141985144 | 0.88709174 | 0.990324517 |
| 0.181130548 | 0.141951957 | 0.887117954 | 0.990324517 |
| 0.327240766 | 0.14194027 | 0.887127185 | 0.990324517 |
| 2.118665154 | -0.141924598 | 0.887139564 | 0.990324517 |
| 2.721396656 | 0.141921242 | 0.887142216 | 0.990324517 |
| 1.061573692 | 0.141920973 | 0.887142428 | 0.990324517 |
| 0.33958978 | 0.141849528 | 0.887198862 | 0.990324517 |
| 1.59050232 | 0.141837474 | 0.887208384 | 0.990324517 |
| 1.098307903 | -0.141807779 | 0.88723184 | 0.990324517 |
| 2.123504065 | 0.141798335 | 0.887239299 | 0.990324517 |
| 0.319393048 | 0.141795918 | 0.887241209 | 0.990324517 |
| 1.373050144 | 0.141790772 | 0.887245273 | 0.990324517 |
| 3.23832108 | -0.141758211 | 0.887270993 | 0.990324517 |
| 0.221139259 | -0.141756055 | 0.887272697 | 0.990324517 |
| 0.641970034 | 0.141738263 | 0.88728675 | 0.990324517 |
| 1.733137188 | 0.141672345 | 0.88733882 | 0.990324517 |
| 1.597284817 | -0.141620173 | 0.887380031 | 0.990324517 |
| 1.597284817 | -0.141620173 | 0.887380031 | 0.990324517 |
| 1.597284817 | -0.141620173 | 0.887380031 | 0.990324517 |
| 2.710464064 | -0.141563885 | 0.887424495 | 0.990324517 |
| 0.410543794 | -0.141532036 | 0.887449654 | 0.990324517 |
| 0.642584101 | 0.141481506 | 0.887489569 | 0.990324517 |
| 0.510598111 | -0.141462613 | 0.887504493 | 0.990324517 |
| 1.147039881 | 0.14145682 | 0.88750907 | 0.990324517 |
| 0.161501107 | -0.1414222 | 0.887536417 | 0.990324517 |
| 2.115149953 | -0.141369466 | 0.887578075 | 0.990324517 |
| 1.207467108 | -0.141343356 | 0.8875987 | 0.990324517 |
| 2.719675738 | -0.141339907 | 0.887601425 | 0.990324517 |
| 0.644318409 | -0.141330038 | 0.887609221 | 0.990324517 |
| 1.192741979 | 0.141280925 | 0.887648018 | 0.990340627 |
| 2.098376543 | -0.141199243 | 0.887712544 | 0.990346231 |
| 0.385761561 | 0.141191511 | 0.887718652 | 0.990346231 |

| | | | |
|---|---|---|---|
| 0.703004693 | -0.141182064 | 0.887726115 | 0.990346231 |
| 0.174163802 | -0.141150556 | 0.887751006 | 0.990346825 |
| 0.621640754 | -0.141119584 | 0.887775473 | 0.990346947 |
| 0.10167778 | 0.141005282 | 0.88786577 | 0.990379947 |
| 2.743183165 | -0.140996025 | 0.887873083 | 0.990379947 |
| 0.392854326 | -0.140912575 | 0.887939008 | 0.990379947 |
| 0.725395822 | 0.140909705 | 0.887941275 | 0.990379947 |
| 3.228044809 | 0.140902385 | 0.887947058 | 0.990379947 |
| 3.231028026 | -0.140897132 | 0.887951208 | 0.990379947 |
| 2.766215423 | -0.140775536 | 0.88804727 | 0.990436002 |
| 0.383487256 | 0.14076831 | 0.888052979 | 0.990436002 |
| 0.531095573 | 0.140703093 | 0.888104502 | 0.990436002 |
| 1.104149953 | 0.140695267 | 0.888110684 | 0.990436002 |
| 0.264858241 | 0.140612175 | 0.888176329 | 0.990436002 |
| 1.65245881 | -0.140493544 | 0.888270053 | 0.990436002 |
| 1.087939302 | 0.140490376 | 0.888272556 | 0.990436002 |
| 0.884470598 | 0.140479276 | 0.888281326 | 0.990436002 |
| 1.672954293 | 0.140388327 | 0.88835318 | 0.990436002 |
| 0.370112213 | -0.140368141 | 0.888369129 | 0.990436002 |
| 0.377535092 | 0.140349826 | 0.888383599 | 0.990436002 |
| 0.249600902 | -0.140343343 | 0.88838872 | 0.990436002 |
| 0.644459533 | -0.14033683 | 0.888393866 | 0.990436002 |
| 0.195183189 | 0.140304776 | 0.888419191 | 0.990436002 |
| 0.244052575 | 0.140275695 | 0.888442167 | 0.990436002 |
| 0.106019669 | 0.140254793 | 0.888458681 | 0.990436002 |
| 0.400437054 | -0.140232609 | 0.888476208 | 0.990436002 |
| 0.827484472 | -0.140194529 | 0.888506295 | 0.990436002 |
| 0.238489758 | 0.140182992 | 0.88851541 | 0.990436002 |
| 2.082507453 | 0.140171115 | 0.888524793 | 0.990436002 |
| 0.115050152 | -0.140146854 | 0.888543962 | 0.990436002 |
| 1.549663883 | -0.140144126 | 0.888546117 | 0.990436002 |
| 2.708148569 | 0.140108397 | 0.888574346 | 0.990436002 |
| 0.112979979 | -0.139961932 | 0.888690068 | 0.990436002 |
| 1.149772437 | 0.139934031 | 0.888712113 | 0.990436002 |
| 0.069879945 | 0.139856214 | 0.888773598 | 0.990436002 |
| 0.213550485 | 0.139834311 | 0.888790904 | 0.990436002 |
| 1.578167278 | 0.139799704 | 0.888818247 | 0.990436002 |
| 0.313663071 | -0.139760402 | 0.888849301 | 0.990436002 |
| 1.635042712 | -0.139682608 | 0.888910768 | 0.990436002 |
| 1.98902287 | -0.139676615 | 0.888915504 | 0.990436002 |
| 0.418581203 | -0.139668718 | 0.888921744 | 0.990436002 |
| 0.390224291 | -0.139654581 | 0.888932914 | 0.990436002 |
| 1.641224787 | 0.139645592 | 0.888940016 | 0.990436002 |
| 3.231544172 | -0.139643628 | 0.888941568 | 0.990436002 |
| 1.637461948 | 0.139592646 | 0.888981852 | 0.990436002 |

| | | | |
|---|---|---|---|
| 0.245377714 | -0.139577575 | 0.888993759 | 0.990436002 |
| 0.975584448 | 0.139508632 | 0.889048235 | 0.990436002 |
| 0.832298502 | -0.139505913 | 0.889050383 | 0.990436002 |
| 0.500064107 | 0.139503598 | 0.889052213 | 0.990436002 |
| 2.135675654 | 0.139436906 | 0.88910491 | 0.990436002 |
| 1.575628362 | -0.139365423 | 0.889161394 | 0.990436002 |
| 0.379384229 | -0.139306075 | 0.88920829 | 0.990436002 |
| 0.104724562 | 0.139294782 | 0.889217213 | 0.990436002 |
| 2.093105363 | -0.139268875 | 0.889237685 | 0.990436002 |
| 0.732249725 | 0.139261531 | 0.889243487 | 0.990436002 |
| 0.396679029 | 0.139235406 | 0.889264131 | 0.990436002 |
| 0.708209439 | 0.13911066 | 0.889362705 | 0.990436002 |
| 3.233770555 | -0.139064132 | 0.889399472 | 0.990436002 |
| 3.233770555 | -0.139064132 | 0.889399472 | 0.990436002 |
| 0.230483631 | -0.139058913 | 0.889403596 | 0.990436002 |
| 2.679511228 | 0.139029252 | 0.889427034 | 0.990436002 |
| 0.361280577 | 0.139006516 | 0.889445 | 0.990436002 |
| 0.677327637 | -0.138848009 | 0.889570256 | 0.990436002 |
| 1.183387511 | -0.138822794 | 0.889590181 | 0.990436002 |
| 0.417416162 | 0.138609255 | 0.889758929 | 0.990436002 |
| 0.406839655 | -0.138598829 | 0.889767169 | 0.990436002 |
| 0.591177535 | -0.138486511 | 0.889855929 | 0.990436002 |
| 0.591177535 | -0.138486511 | 0.889855929 | 0.990436002 |
| 0.591177535 | -0.138486511 | 0.889855929 | 0.990436002 |
| 0.591177535 | -0.138486511 | 0.889855929 | 0.990436002 |
| 0.281149983 | -0.13844019 | 0.889892536 | 0.990436002 |
| 0.398222305 | -0.138404334 | 0.889920872 | 0.990436002 |
| 2.136401003 | -0.138403576 | 0.889921471 | 0.990436002 |
| 0.239365346 | 0.138398959 | 0.889925119 | 0.990436002 |
| 0.404855778 | -0.138371183 | 0.889947071 | 0.990436002 |
| 0.452289022 | -0.138318136 | 0.889988993 | 0.990436002 |
| 0.347251425 | -0.138292967 | 0.890008884 | 0.990436002 |
| 0.379587051 | 0.138221815 | 0.890065115 | 0.990436002 |
| 2.76051997 | -0.138212287 | 0.890072645 | 0.990436002 |
| 1.63649372 | -0.138194718 | 0.890086529 | 0.990436002 |
| 0.713461481 | 0.138178981 | 0.890098967 | 0.990436002 |
| 0.533801167 | 0.13816469 | 0.890110261 | 0.990436002 |
| 0.262482728 | 0.138149619 | 0.890122172 | 0.990436002 |
| 0.150458097 | 0.138111644 | 0.890152184 | 0.990436002 |
| 0.688450424 | -0.138064373 | 0.890189542 | 0.990436002 |
| 0.098794947 | 0.138049574 | 0.890201238 | 0.990436002 |
| 1.602869732 | -0.138024113 | 0.89022136 | 0.990436002 |
| 0.150422838 | 0.137889485 | 0.890327761 | 0.990436002 |
| 0.472322448 | 0.137872779 | 0.890340964 | 0.990436002 |
| 0.685771091 | -0.137834002 | 0.890371611 | 0.990436002 |

| | | | |
|---|---|---|---|
| 0.618833186 | -0.137791651 | 0.890405083 | 0.990436002 |
| 0.828022881 | -0.137751841 | 0.890436546 | 0.990436002 |
| 1.127176767 | 0.137705293 | 0.890473336 | 0.990436002 |
| 2.699053582 | 0.137664398 | 0.890505658 | 0.990436002 |
| 0.204454746 | -0.137599093 | 0.890557272 | 0.990436002 |
| 0.218682414 | -0.137584925 | 0.89056847 | 0.990436002 |
| 0.392492751 | -0.137569644 | 0.890580548 | 0.990436002 |
| 2.06441931 | 0.137547815 | 0.890597801 | 0.990436002 |
| 0.207008198 | 0.137511086 | 0.890626831 | 0.990436002 |
| 3.233095524 | -0.137490134 | 0.89064339 | 0.990436002 |
| 1.114632027 | -0.137481891 | 0.890649906 | 0.990436002 |
| 2.583112047 | 0.137481134 | 0.890650504 | 0.990436002 |
| 0.13694295 | 0.137408544 | 0.890707878 | 0.990436002 |
| 2.683990955 | -0.137404199 | 0.890711313 | 0.990436002 |
| 0.161358545 | 0.137307655 | 0.89078762 | 0.990436002 |
| 0.457945376 | -0.137288824 | 0.890802504 | 0.990436002 |
| 0.435088186 | -0.137248438 | 0.890834425 | 0.990436002 |
| 0.15871229 | -0.137229683 | 0.89084925 | 0.990436002 |
| 0.699729997 | 0.13719773 | 0.890874505 | 0.990436002 |
| 2.170828417 | 0.137189463 | 0.890881039 | 0.990436002 |
| 1.250767992 | -0.137123326 | 0.890933315 | 0.990436002 |
| 0.915494078 | 0.137074985 | 0.890971525 | 0.990436002 |
| 0.176972411 | -0.13706116 | 0.890982452 | 0.990436002 |
| 0.224534565 | 0.137055311 | 0.890987076 | 0.990436002 |
| 2.693970824 | 0.136884367 | 0.891122196 | 0.990436002 |
| 0.191927607 | -0.136782207 | 0.891202948 | 0.990436002 |
| 0.180655761 | -0.136673412 | 0.891288946 | 0.990436002 |
| 2.223434419 | -0.136641843 | 0.891313901 | 0.990436002 |
| 0.77481516 | -0.13659241 | 0.891352977 | 0.990436002 |
| 1.680002934 | 0.136533939 | 0.891399196 | 0.990436002 |
| 0.354264333 | -0.1365331 | 0.89139986 | 0.990436002 |
| 0.759518677 | 0.136466513 | 0.891452495 | 0.990436002 |
| 0.076748609 | -0.13644707 | 0.891467865 | 0.990436002 |
| 0.061370103 | -0.136433963 | 0.891478226 | 0.990436002 |
| 1.594286091 | -0.136408107 | 0.891498665 | 0.990436002 |
| 1.666188442 | -0.136377902 | 0.891522542 | 0.990436002 |
| 2.168189096 | 0.136365506 | 0.891532341 | 0.990436002 |
| 0.33623627 | -0.136351186 | 0.891543661 | 0.990436002 |
| 0.389399193 | -0.136323707 | 0.891565384 | 0.990436002 |
| 0.238156164 | 0.136288975 | 0.891592839 | 0.990436002 |
| 1.128482772 | -0.13617892 | 0.891679839 | 0.990436002 |
| 0.589569282 | 0.136114208 | 0.891730995 | 0.990436002 |
| 3.232636562 | -0.136065425 | 0.89176956 | 0.990436002 |
| 0.124785088 | -0.13604243 | 0.891787739 | 0.990436002 |
| 0.349000086 | -0.135998327 | 0.891822604 | 0.990436002 |

| | | | |
|---|---|---|---|
| 1.20362624 | -0.135972111 | 0.891843329 | 0.990436002 |
| 2.711100957 | 0.135969531 | 0.891845368 | 0.990436002 |
| 0.096093347 | 0.135936972 | 0.891871107 | 0.990436002 |
| 2.749163618 | -0.135902427 | 0.891898417 | 0.990436002 |
| 0.74026582 | 0.135901646 | 0.891899034 | 0.990436002 |
| 2.690869831 | -0.135855073 | 0.891935853 | 0.990436002 |
| 0.067684534 | 0.135815529 | 0.891967115 | 0.990436002 |
| 2.684904163 | 0.135754066 | 0.892015704 | 0.990436002 |
| 1.218152271 | 0.135733178 | 0.892032218 | 0.990436002 |
| 0.506152072 | 0.135715345 | 0.892046316 | 0.990436002 |
| 0.328410048 | 0.135681162 | 0.89207334 | 0.990436002 |
| 1.612731261 | -0.135672633 | 0.892080083 | 0.990436002 |
| 2.654464203 | 0.135671559 | 0.892080933 | 0.990436002 |
| 1.48757107 | -0.135645667 | 0.892101402 | 0.990436002 |
| 3.238631655 | 0.135584566 | 0.892149708 | 0.990436002 |
| 1.126896045 | -0.135576089 | 0.892156409 | 0.990436002 |
| 2.649432582 | -0.135563366 | 0.892166468 | 0.990436002 |
| 0.158502604 | -0.135540112 | 0.892184852 | 0.990436002 |
| 0.165693258 | -0.135524101 | 0.89219751 | 0.990436002 |
| 0.570504557 | 0.135492913 | 0.892222167 | 0.990436002 |
| 2.73628359 | 0.13538609 | 0.892306622 | 0.990436002 |
| 0.352023846 | 0.135381983 | 0.892309869 | 0.990436002 |
| 2.167110152 | -0.1353747 | 0.892315626 | 0.990436002 |
| 0.545084684 | -0.135317227 | 0.892361065 | 0.990436002 |
| 0.075004171 | 0.1352957 | 0.892378084 | 0.990436002 |
| 0.175830994 | -0.135268418 | 0.892399654 | 0.990436002 |
| 0.331671557 | -0.135266941 | 0.892400822 | 0.990436002 |
| 1.672292794 | 0.135265941 | 0.892401613 | 0.990436002 |
| 0.283943386 | 0.135253652 | 0.892411329 | 0.990436002 |
| 3.236306898 | -0.135177515 | 0.892471524 | 0.990436002 |
| 1.070897254 | 0.135113617 | 0.892522044 | 0.990436002 |
| 0.586415256 | -0.1350955 | 0.892536368 | 0.990436002 |
| 0.189245187 | -0.135084563 | 0.892545015 | 0.990436002 |
| 2.076744003 | 0.135004813 | 0.892608069 | 0.990436002 |
| 0.479855314 | -0.134969871 | 0.892635696 | 0.990436002 |
| 1.624247642 | 0.134951266 | 0.892650406 | 0.990436002 |
| 1.08968772 | 0.134926557 | 0.892669942 | 0.990436002 |
| 0.195562496 | 0.134903095 | 0.892688493 | 0.990436002 |
| 0.142971305 | 0.134881042 | 0.892705929 | 0.990436002 |
| 1.666679834 | -0.134815181 | 0.892758003 | 0.990436002 |
| 2.648540162 | -0.134782435 | 0.892783894 | 0.990436002 |
| 0.187032821 | 0.134771089 | 0.892792865 | 0.990436002 |
| 0.403774788 | -0.134696933 | 0.892851498 | 0.990436002 |
| 1.310461946 | 0.134671644 | 0.892871494 | 0.990436002 |
| 1.557120885 | 0.134647333 | 0.892890716 | 0.990436002 |

| | | | |
| --- | --- | --- | --- |
| 1.646710267 | 0.134573298 | 0.892949255 | 0.990436002 |
| 1.548574633 | -0.134560627 | 0.892959273 | 0.990436002 |
| 2.68562926 | 0.134479038 | 0.893023786 | 0.990436002 |
| 3.230633002 | -0.134452786 | 0.893044544 | 0.990436002 |
| 3.230633002 | -0.134452786 | 0.893044544 | 0.990436002 |
| 0.325974625 | -0.134424355 | 0.893067024 | 0.990436002 |
| 0.405873396 | 0.134411033 | 0.893077558 | 0.990436002 |
| 0.240537976 | -0.134390858 | 0.89309351 | 0.990436002 |
| 1.643913408 | 0.134382303 | 0.893100275 | 0.990436002 |
| 0.400778841 | -0.134374149 | 0.893106723 | 0.990436002 |
| 2.138430354 | 0.134373839 | 0.893106967 | 0.990436002 |
| 3.240886228 | 0.134336034 | 0.893136861 | 0.990436002 |
| 3.230339657 | 0.13432293 | 0.893147222 | 0.990436002 |
| 3.230339657 | 0.13432293 | 0.893147222 | 0.990436002 |
| 2.05509621 | 0.134318095 | 0.893151045 | 0.990436002 |
| 0.226282152 | -0.134315378 | 0.893153194 | 0.990436002 |
| 0.52007109 | 0.134226788 | 0.893223244 | 0.990436002 |
| 2.659295407 | 0.134224353 | 0.893225169 | 0.990436002 |
| 0.273413938 | -0.134202957 | 0.893242088 | 0.990436002 |
| 0.185367494 | -0.134201351 | 0.893243358 | 0.990436002 |
| 1.718485079 | -0.134193213 | 0.893249793 | 0.990436002 |
| 1.318709366 | 0.134192847 | 0.893250082 | 0.990436002 |
| 0.367255771 | 0.134132364 | 0.893297908 | 0.990436002 |
| 0.324887679 | 0.13411998 | 0.8933077 | 0.990436002 |
| 0.395884137 | -0.134066648 | 0.893349873 | 0.990436002 |
| 3.235497811 | -0.134039222 | 0.89337156 | 0.990436002 |
| 0.4578027 | -0.134020422 | 0.893386425 | 0.990436002 |
| 0.752891031 | 0.133950326 | 0.893441855 | 0.990436002 |
| 2.719448734 | 0.133940019 | 0.893450005 | 0.990436002 |
| 0.568809802 | -0.133905469 | 0.893477325 | 0.990436002 |
| 0.514243281 | 0.13388833 | 0.893490879 | 0.990436002 |
| 1.100328151 | -0.133870035 | 0.893505346 | 0.990436002 |
| 1.079993997 | 0.133869207 | 0.893506001 | 0.990436002 |
| 1.665588566 | 0.133865784 | 0.893508707 | 0.990436002 |
| 0.172399208 | -0.133859547 | 0.893513639 | 0.990436002 |
| 3.234622507 | -0.133857457 | 0.893515292 | 0.990436002 |
| 1.068746778 | 0.133838235 | 0.893530492 | 0.990436002 |
| 1.754557601 | -0.133784859 | 0.8935727 | 0.990436002 |
| 0.450337045 | 0.133748501 | 0.893601451 | 0.990436002 |
| 2.695022233 | 0.133739913 | 0.893608242 | 0.990436002 |
| 1.615736565 | 0.133699105 | 0.893640513 | 0.990436002 |
| 0.101659795 | 0.133697052 | 0.893642137 | 0.990436002 |
| 0.30154573 | -0.133695999 | 0.893642969 | 0.990436002 |
| 0.364319691 | 0.133682295 | 0.893653806 | 0.990436002 |
| 0.614212289 | -0.133680345 | 0.893655348 | 0.990436002 |

| | | | |
|---|---|---|---|
| 3.239280689 | 0.133666493 | 0.893666302 | 0.990436002 |
| 0.430516452 | 0.13366565 | 0.893666968 | 0.990436002 |
| 0.568407555 | -0.133652761 | 0.893677161 | 0.990436002 |
| 0.385064913 | -0.133638972 | 0.893688065 | 0.990436002 |
| 0.431262924 | 0.133555633 | 0.893753969 | 0.990436002 |
| 1.681323226 | 0.133514051 | 0.893786852 | 0.990436002 |
| 0.322179435 | 0.133454474 | 0.893833966 | 0.990436002 |
| 0.194038799 | -0.13345118 | 0.893836572 | 0.990436002 |
| 0.302568209 | 0.13344833 | 0.893838825 | 0.990436002 |
| 0.377722219 | -0.133404781 | 0.893873264 | 0.990436002 |
| 0.09236962 | -0.133397668 | 0.89387889 | 0.990436002 |
| 0.684154285 | -0.133394721 | 0.89388122 | 0.990436002 |
| 0.518165734 | -0.133325747 | 0.893935766 | 0.990436002 |
| 0.758115063 | 0.133303603 | 0.893953278 | 0.990436002 |
| 2.733806224 | 0.133299032 | 0.893956893 | 0.990436002 |
| 2.733806224 | 0.133299032 | 0.893956893 | 0.990436002 |
| 1.584500421 | -0.133296056 | 0.893959246 | 0.990436002 |
| 0.741619707 | -0.133280823 | 0.893971293 | 0.990436002 |
| 0.31210487 | -0.133265482 | 0.893983426 | 0.990436002 |
| 1.184616777 | 0.133254257 | 0.893992302 | 0.990436002 |
| 0.99500826 | -0.133199678 | 0.894035466 | 0.990436002 |
| 2.718031929 | 0.133182777 | 0.894048832 | 0.990436002 |
| 0.085080601 | -0.133072882 | 0.894135741 | 0.990436002 |
| 0.163715618 | 0.133063037 | 0.894143528 | 0.990436002 |
| 0.351283678 | -0.132995274 | 0.894197118 | 0.990436002 |
| 1.090997306 | -0.132960159 | 0.894224889 | 0.990436002 |
| 0.136536685 | 0.132926487 | 0.894251519 | 0.990436002 |
| 0.250766735 | -0.132900188 | 0.894272318 | 0.990436002 |
| 2.095256475 | -0.132844419 | 0.894316424 | 0.990436002 |
| 3.240479435 | 0.132841286 | 0.894318902 | 0.990436002 |
| 1.542927738 | -0.132794519 | 0.894355889 | 0.990436002 |
| 0.346302909 | -0.13279286 | 0.894357201 | 0.990436002 |
| 0.359146427 | 0.13273526 | 0.894402756 | 0.990436002 |
| 0.238266004 | 0.13272903 | 0.894407683 | 0.990436002 |
| 0.250093156 | -0.13271684 | 0.894417324 | 0.990436002 |
| 0.294344581 | -0.132702818 | 0.894428414 | 0.990436002 |
| 1.012920756 | 0.132595123 | 0.89451359 | 0.990436002 |
| 2.097563577 | -0.132580985 | 0.894524772 | 0.990436002 |
| 0.362423715 | 0.132479239 | 0.894605243 | 0.990436002 |
| 0.163737275 | -0.132461284 | 0.894619444 | 0.990436002 |
| 1.66332121 | 0.132453606 | 0.894625517 | 0.990436002 |
| 0.570377199 | -0.132431564 | 0.89464295 | 0.990436002 |
| 2.102500859 | -0.132387933 | 0.894677459 | 0.990436002 |
| 0.264081634 | -0.132361627 | 0.894698265 | 0.990436002 |
| 2.130725291 | 0.132352892 | 0.894705173 | 0.990436002 |

| | | | |
|---|---|---|---|
| 1.683654873 | 0.132350389 | 0.894707153 | 0.990436002 |
| 0.137452492 | -0.132349434 | 0.894707908 | 0.990436002 |
| 2.674742893 | -0.132346791 | 0.894709999 | 0.990436002 |
| 0.637832332 | 0.132314762 | 0.894735331 | 0.990436002 |
| 2.087566658 | 0.132271016 | 0.894769932 | 0.990436002 |
| 0.528153388 | 0.132255829 | 0.894781943 | 0.990436002 |
| 1.325220071 | 0.132243412 | 0.894791765 | 0.990436002 |
| 3.237641975 | -0.132192272 | 0.894832213 | 0.990436002 |
| 0.381493558 | -0.132144241 | 0.894870204 | 0.990436002 |
| 1.463687948 | -0.132142616 | 0.894871488 | 0.990436002 |
| 3.227370139 | -0.132139318 | 0.894874097 | 0.990436002 |
| 0.594444557 | -0.132122936 | 0.894887055 | 0.990436002 |
| 1.680987578 | 0.132002226 | 0.894982531 | 0.990436002 |
| 1.589700673 | -0.131897668 | 0.895065233 | 0.990436002 |
| 2.741594918 | 0.131892 | 0.895069717 | 0.990436002 |
| 0.445425738 | -0.131842398 | 0.895108951 | 0.990436002 |
| 0.21973695 | 0.131789526 | 0.895150771 | 0.990436002 |
| 0.224733808 | -0.131737024 | 0.895192299 | 0.990436002 |
| 0.274815004 | -0.131735837 | 0.895193239 | 0.990436002 |
| 0.674639812 | -0.131728157 | 0.895199314 | 0.990436002 |
| 2.046832571 | -0.131721807 | 0.895204336 | 0.990436002 |
| 0.19519486 | -0.131694592 | 0.895225863 | 0.990436002 |
| 0.583566712 | 0.131687025 | 0.895231849 | 0.990436002 |
| 0.308897772 | 0.131665344 | 0.895248998 | 0.990436002 |
| 0.504416997 | 0.131650897 | 0.895260425 | 0.990436002 |
| 1.188591793 | 0.131638742 | 0.89527004 | 0.990436002 |
| 0.114906627 | -0.131599108 | 0.895301391 | 0.990436002 |
| 0.306044703 | -0.131573046 | 0.895322006 | 0.990436002 |
| 0.372448246 | 0.131562275 | 0.895330527 | 0.990436002 |
| 1.647021069 | 0.131512891 | 0.895369589 | 0.990436002 |
| 3.240452087 | 0.131478736 | 0.895396607 | 0.990436002 |
| 0.21084609 | -0.13145508 | 0.895415319 | 0.990436002 |
| 3.230834108 | 0.131417743 | 0.895444853 | 0.990436002 |
| 0.107554798 | 0.131411172 | 0.895450052 | 0.990436002 |
| 0.446987285 | 0.13138633 | 0.895469702 | 0.990436002 |
| 0.392320178 | -0.131374517 | 0.895479046 | 0.990436002 |
| 0.698543731 | 0.131369514 | 0.895483004 | 0.990436002 |
| 0.670776301 | 0.131362115 | 0.895488857 | 0.990436002 |
| 2.667013906 | -0.131280353 | 0.895553533 | 0.990436002 |
| 0.332797435 | -0.131254417 | 0.89557405 | 0.990436002 |
| 0.407916837 | 0.131189165 | 0.895625667 | 0.990436002 |
| 2.100093727 | 0.131188814 | 0.895625945 | 0.990436002 |
| 3.236506003 | -0.131139576 | 0.895664894 | 0.990436002 |
| 2.719412702 | 0.131111511 | 0.895687096 | 0.990436002 |
| 0.675717771 | 0.13107154 | 0.895718715 | 0.990436002 |

| | | | |
| --- | --- | --- | --- |
| 1.084617134 | 0.131054611 | 0.895732107 | 0.990436002 |
| 0.099377409 | -0.13100476 | 0.895771542 | 0.990436002 |
| 0.064718018 | 0.130996603 | 0.895777994 | 0.990436002 |
| 2.142152892 | 0.130912792 | 0.895844295 | 0.990436002 |
| 2.162866736 | -0.130878035 | 0.895871791 | 0.990436002 |
| 0.41352228 | 0.130854724 | 0.895890232 | 0.990436002 |
| 0.492618079 | -0.130838194 | 0.895903308 | 0.990436002 |
| 3.239397822 | -0.130762298 | 0.895963349 | 0.990436002 |
| 0.456022615 | 0.130721566 | 0.895995572 | 0.990436002 |
| 0.098355979 | -0.130709827 | 0.896004858 | 0.990436002 |
| 0.912183162 | 0.130680245 | 0.89602826 | 0.990436002 |
| 3.230046009 | 0.130661395 | 0.896043173 | 0.990436002 |
| 1.124765765 | -0.130606157 | 0.896086872 | 0.990436002 |
| 0.225787157 | 0.130592717 | 0.896097504 | 0.990436002 |
| 0.537636993 | 0.130503734 | 0.8961679 | 0.990436002 |
| 2.155267772 | 0.13047929 | 0.896187238 | 0.990436002 |
| 0.236480516 | -0.130473562 | 0.89619177 | 0.990436002 |
| 2.127613123 | -0.130467509 | 0.896196558 | 0.990436002 |
| 0.790035829 | -0.130423856 | 0.896231094 | 0.990436002 |
| 0.323016123 | 0.130397029 | 0.896252317 | 0.990436002 |
| 0.665082241 | 0.130371758 | 0.89627231 | 0.990436002 |
| 2.689734536 | -0.130371477 | 0.896272532 | 0.990436002 |
| 0.151510109 | -0.130343513 | 0.896294655 | 0.990436002 |
| 1.629182487 | 0.130341012 | 0.896296634 | 0.990436002 |
| 1.124569499 | 0.130339196 | 0.896298071 | 0.990436002 |
| 0.502201897 | 0.130324349 | 0.896309817 | 0.990436002 |
| 2.139243887 | 0.130319877 | 0.896313354 | 0.990436002 |
| 0.484317728 | -0.130310695 | 0.896320619 | 0.990436002 |
| 0.380756795 | 0.130283933 | 0.896341791 | 0.990436002 |
| 0.565846126 | 0.13028215 | 0.896343202 | 0.990436002 |
| 2.716319736 | -0.130281674 | 0.896343578 | 0.990436002 |
| 2.740399299 | -0.130249443 | 0.896369078 | 0.990436002 |
| 2.16372941 | -0.130234306 | 0.896381053 | 0.990436002 |
| 0.536726046 | 0.130116197 | 0.896474496 | 0.990436002 |
| 1.20482479 | 0.130074204 | 0.896507719 | 0.990436002 |
| 1.59259333 | 0.130064744 | 0.896515203 | 0.990436002 |
| 1.202112205 | 0.130005659 | 0.896561949 | 0.990436002 |
| 0.344470037 | -0.129865382 | 0.896672934 | 0.990436002 |
| 2.774476822 | -0.129864153 | 0.896673906 | 0.990436002 |
| 2.102165747 | 0.129855454 | 0.896680788 | 0.990436002 |
| 1.624026137 | -0.129800721 | 0.896724092 | 0.990436002 |
| 0.262288534 | -0.129778515 | 0.896741661 | 0.990436002 |
| 3.239370186 | 0.129774796 | 0.896744604 | 0.990436002 |
| 3.240837448 | -0.129758117 | 0.896757801 | 0.990436002 |
| 0.438020522 | -0.129747255 | 0.896766395 | 0.990436002 |

| | | | |
|---|---|---|---|
| 1.337309131 | -0.129677981 | 0.896821204 | 0.990436002 |
| 0.517394394 | -0.129675302 | 0.896823324 | 0.990436002 |
| 0.280454329 | 0.129658072 | 0.896836956 | 0.990436002 |
| 0.981565629 | -0.129603751 | 0.896879935 | 0.990436002 |
| 2.124349196 | -0.129556553 | 0.89691728 | 0.990436002 |
| 2.760447631 | -0.129528668 | 0.896939342 | 0.990436002 |
| 1.288566746 | -0.129486751 | 0.896972508 | 0.990436002 |
| 0.320873586 | -0.12945131 | 0.897000549 | 0.990436002 |
| 0.461307232 | 0.129421652 | 0.897024016 | 0.990436002 |
| 0.566191923 | 0.129416654 | 0.89702797 | 0.990436002 |
| 0.372408201 | -0.129315368 | 0.897108112 | 0.990436002 |
| 0.123657704 | 0.129265958 | 0.897147207 | 0.990436002 |
| 0.67203037 | -0.129259756 | 0.897152114 | 0.990436002 |
| 0.450149721 | -0.129234953 | 0.897171739 | 0.990436002 |
| 0.513734246 | -0.129208295 | 0.897192833 | 0.990436002 |
| 1.060349585 | 0.129190065 | 0.897207257 | 0.990436002 |
| 1.539068012 | -0.129055017 | 0.897314115 | 0.990436002 |
| 0.11825102 | -0.129048607 | 0.897319188 | 0.990436002 |
| 0.52241085 | -0.12900698 | 0.897352126 | 0.990436002 |
| 2.129183059 | -0.129004386 | 0.897354178 | 0.990436002 |
| 0.436946088 | -0.128973076 | 0.897378953 | 0.990436002 |
| 0.519423485 | -0.12895807 | 0.897390827 | 0.990436002 |
| 0.316290827 | -0.128940668 | 0.897404597 | 0.990436002 |
| 0.062732176 | -0.128893294 | 0.897442083 | 0.990436002 |
| 1.500893394 | -0.128885344 | 0.897448373 | 0.990436002 |
| 3.23129567 | 0.128867174 | 0.897462751 | 0.990436002 |
| 0.317231426 | 0.128805538 | 0.897511523 | 0.990436002 |
| 0.22457408 | -0.128779119 | 0.897532429 | 0.990436002 |
| 1.688914121 | -0.128758584 | 0.897548678 | 0.990436002 |
| 0.576986533 | -0.128737076 | 0.897565697 | 0.990436002 |
| 0.283370943 | 0.128714309 | 0.897583713 | 0.990436002 |
| 2.133198107 | -0.128706592 | 0.897589819 | 0.990436002 |
| 0.667405561 | -0.128682159 | 0.897609153 | 0.990436002 |
| 1.205609143 | -0.128680929 | 0.897610127 | 0.990436002 |
| 0.52410632 | 0.128628661 | 0.897651486 | 0.990436002 |
| 1.65406111 | -0.128614996 | 0.8976623 | 0.990436002 |
| 0.137678971 | -0.128613295 | 0.897663646 | 0.990436002 |
| 1.56631886 | -0.128569593 | 0.897698228 | 0.990436002 |
| 0.112779465 | 0.128515884 | 0.897740729 | 0.990436002 |
| 0.338974409 | -0.128515511 | 0.897741024 | 0.990436002 |
| 0.150199439 | 0.128501676 | 0.897751972 | 0.990436002 |
| 0.791746071 | -0.128499076 | 0.897754029 | 0.990436002 |
| 0.772288899 | -0.128460981 | 0.897784175 | 0.990436002 |
| 1.329625402 | 0.128430466 | 0.897808322 | 0.990436002 |
| 0.129025519 | -0.128402623 | 0.897830355 | 0.990436002 |

| | | | |
|---|---|---|---|
| 2.682103502 | 0.128356913 | 0.897866527 | 0.990436002 |
| 1.590415235 | -0.128351499 | 0.897870812 | 0.990436002 |
| 0.141030021 | 0.128341265 | 0.89787891 | 0.990436002 |
| 0.554000648 | -0.128335025 | 0.897883849 | 0.990436002 |
| 1.21388906 | -0.128327486 | 0.897889814 | 0.990436002 |
| 0.363609663 | -0.128317396 | 0.897897799 | 0.990436002 |
| 3.232893917 | -0.128279663 | 0.897927659 | 0.990436002 |
| 0.166182448 | 0.128244346 | 0.897955607 | 0.990436002 |
| 0.788171581 | 0.128229477 | 0.897967373 | 0.990436002 |
| 0.150937986 | -0.128201457 | 0.897989547 | 0.990436002 |
| 2.777921573 | -0.12819512 | 0.897994562 | 0.990436002 |
| 0.155909893 | -0.128140548 | 0.898037748 | 0.990436002 |
| 0.720309286 | -0.128101565 | 0.898068597 | 0.990436002 |
| 1.080897836 | 0.128043489 | 0.898114557 | 0.990436002 |
| 0.370879827 | -0.128037881 | 0.898118995 | 0.990436002 |
| 1.560616105 | -0.128019576 | 0.898133481 | 0.990436002 |
| 1.173672919 | 0.128009443 | 0.8981415 | 0.990436002 |
| 2.679125026 | 0.128004697 | 0.898145256 | 0.990436002 |
| 1.067052709 | 0.127970596 | 0.898172243 | 0.990436002 |
| 2.111885133 | -0.127967687 | 0.898174545 | 0.990436002 |
| 1.714701671 | 0.127905513 | 0.898223748 | 0.990436002 |
| 2.053356327 | -0.127853274 | 0.898265089 | 0.990436002 |
| 2.702250868 | -0.127815734 | 0.898294798 | 0.990436002 |
| 0.204317255 | -0.127724826 | 0.898366743 | 0.990436002 |
| 1.147412619 | -0.127669369 | 0.898410632 | 0.990436002 |
| 0.345436619 | 0.127652429 | 0.898424038 | 0.990436002 |
| 0.080015518 | 0.127638722 | 0.898434886 | 0.990436002 |
| 0.250909291 | 0.1276202 | 0.898449544 | 0.990436002 |
| 0.357728905 | -0.12761502 | 0.898453644 | 0.990436002 |
| 0.331465105 | -0.127577816 | 0.898483088 | 0.990436002 |
| 2.699380991 | 0.127571759 | 0.898487882 | 0.990436002 |
| 0.229539356 | 0.127534482 | 0.898517384 | 0.990436002 |
| 0.995757252 | 0.127533738 | 0.898517972 | 0.990436002 |
| 0.255487068 | 0.127527713 | 0.898522741 | 0.990436002 |
| 0.317975454 | -0.127498272 | 0.898546041 | 0.990436002 |
| 0.605210927 | 0.127497161 | 0.89854692 | 0.990436002 |
| 0.247216422 | -0.127452394 | 0.89858235 | 0.990436002 |
| 3.229577097 | -0.127392734 | 0.898629567 | 0.990436002 |
| 0.853117478 | 0.127380595 | 0.898639174 | 0.990436002 |
| 0.793730721 | 0.127332155 | 0.898677511 | 0.990436002 |
| 0.373365492 | 0.127319412 | 0.898687596 | 0.990436002 |
| 0.237285732 | 0.127314753 | 0.898691284 | 0.990436002 |
| 0.515706578 | 0.127289565 | 0.898711219 | 0.990436002 |
| 1.105192593 | -0.127272148 | 0.898725004 | 0.990436002 |
| 0.676180566 | 0.127247764 | 0.898744302 | 0.990436002 |

| | | | |
|---|---|---|---|
| 2.115120648 | -0.127134363 | 0.898834054 | 0.990470916 |
| 0.472014895 | -0.127071346 | 0.89888393 | 0.990470916 |
| 0.177584427 | -0.12700444 | 0.898936885 | 0.990470916 |
| 0.548476193 | 0.126996195 | 0.898943411 | 0.990470916 |
| 1.60794252 | -0.126952324 | 0.898978133 | 0.990470916 |
| 1.637553639 | -0.126941653 | 0.898986579 | 0.990470916 |
| 0.624476976 | 0.126911414 | 0.899010513 | 0.990470916 |
| 0.410106388 | -0.126826864 | 0.899077433 | 0.990470916 |
| 1.305557809 | -0.12678322 | 0.899111977 | 0.990470916 |
| 3.233258305 | 0.126736282 | 0.899149129 | 0.990470916 |
| 0.148965423 | -0.126675012 | 0.899197624 | 0.990470916 |
| 0.07950492 | 0.12666962 | 0.899201892 | 0.990470916 |
| 2.209075616 | -0.126649343 | 0.899217941 | 0.990470916 |
| 0.430383111 | 0.126611942 | 0.899247544 | 0.990470916 |
| 2.678462053 | 0.126587298 | 0.899267051 | 0.990470916 |
| 1.146096571 | 0.126547389 | 0.89929864 | 0.990470916 |
| 2.100264921 | 0.126530872 | 0.899311713 | 0.990470916 |
| 2.083732088 | 0.126503432 | 0.899333432 | 0.990470916 |
| 0.146877075 | -0.12649745 | 0.899338168 | 0.990470916 |
| 0.511015396 | -0.126492343 | 0.89934221 | 0.990470916 |
| 0.153990318 | 0.126481259 | 0.899350983 | 0.990470916 |
| 0.116511345 | -0.126358463 | 0.89944818 | 0.990470916 |
| 0.563628411 | 0.12634121 | 0.899461837 | 0.990470916 |
| 0.130029476 | -0.126327037 | 0.899473055 | 0.990470916 |
| 0.560367089 | -0.126279969 | 0.899510311 | 0.990470916 |
| 0.749929748 | -0.126271963 | 0.899516649 | 0.990470916 |
| 0.661433322 | 0.126262603 | 0.899524058 | 0.990470916 |
| 0.735364534 | 0.126259937 | 0.899526168 | 0.990470916 |
| 1.519288196 | 0.126195988 | 0.899576787 | 0.990470916 |
| 0.459508725 | 0.126174418 | 0.899593861 | 0.990470916 |
| 0.665533889 | -0.12616335 | 0.899602622 | 0.990470916 |
| 0.323399743 | -0.126155335 | 0.899608966 | 0.990470916 |
| 1.029585349 | -0.126147245 | 0.89961537 | 0.990470916 |
| 0.339479802 | -0.126146063 | 0.899616306 | 0.990470916 |
| 0.818074213 | -0.126130505 | 0.899628621 | 0.990470916 |
| 3.227046731 | 0.12604414 | 0.899696985 | 0.990500888 |
| 1.146708306 | -0.126009819 | 0.899724152 | 0.990500888 |
| 3.234448534 | 0.125997971 | 0.899733531 | 0.990500888 |
| 0.331300429 | 0.125950642 | 0.899770996 | 0.990500888 |
| 1.156688383 | -0.125942232 | 0.899777652 | 0.990500888 |
| 1.040881579 | 0.125821222 | 0.899873442 | 0.990579516 |
| 1.583622948 | -0.125689906 | 0.899977393 | 0.990667122 |
| 2.122026238 | -0.125594609 | 0.900052831 | 0.990677439 |
| 0.205289891 | 0.125592323 | 0.90005464 | 0.990677439 |
| 0.509559174 | 0.125585725 | 0.900059864 | 0.990677439 |

| | | | |
|---|---|---|---|
| 0.066120539 | -0.125536301 | 0.900098989 | 0.99067923 |
| 1.161026354 | 0.125518273 | 0.90011326 | 0.99067923 |
| 0.115808515 | 0.125485101 | 0.90013952 | 0.99067923 |
| 0.555332927 | 0.125454295 | 0.900163907 | 0.99067923 |
| 0.737480169 | 0.12542977 | 0.900183321 | 0.99067923 |
| 2.074649641 | 0.125124239 | 0.900425194 | 0.99080477 |
| 3.234870338 | 0.124997735 | 0.900525343 | 0.99080477 |
| 0.088031694 | -0.124981274 | 0.900538375 | 0.99080477 |
| 1.20222554 | 0.124973543 | 0.900544496 | 0.99080477 |
| 1.121757752 | -0.124859323 | 0.900634922 | 0.99080477 |
| 0.274462375 | -0.124823203 | 0.900663518 | 0.99080477 |
| 1.641168758 | -0.124822358 | 0.900664187 | 0.99080477 |
| 0.448327692 | -0.124820112 | 0.900665965 | 0.99080477 |
| 1.6976434 | -0.124801216 | 0.900680925 | 0.99080477 |
| 0.710911934 | 0.124702937 | 0.900758732 | 0.99080477 |
| 0.482905997 | -0.124688771 | 0.900769948 | 0.99080477 |
| 0.751870885 | 0.124663454 | 0.900789991 | 0.99080477 |
| 0.625357493 | 0.124576885 | 0.900858529 | 0.99080477 |
| 1.560392534 | 0.124560938 | 0.900871154 | 0.99080477 |
| 1.5846038 | 0.124559837 | 0.900872026 | 0.99080477 |
| 3.234053844 | 0.124550623 | 0.900879321 | 0.99080477 |
| 1.602573448 | -0.124483307 | 0.900932617 | 0.99080477 |
| 3.234348162 | -0.124463715 | 0.900948128 | 0.99080477 |
| 0.454736044 | 0.124459606 | 0.900951382 | 0.99080477 |
| 0.707838098 | 0.124453995 | 0.900955824 | 0.99080477 |
| 1.537713224 | -0.124426287 | 0.900977761 | 0.99080477 |
| 0.410254633 | 0.124426126 | 0.900977888 | 0.99080477 |
| 0.853033879 | -0.124403468 | 0.900995828 | 0.99080477 |
| 1.016902719 | 0.124355602 | 0.901033725 | 0.99080477 |
| 0.137740515 | -0.124267688 | 0.90110333 | 0.99080477 |
| 0.287154555 | 0.124219849 | 0.901141207 | 0.99080477 |
| 0.149156024 | 0.124217703 | 0.901142906 | 0.99080477 |
| 3.233389103 | -0.124209823 | 0.901149145 | 0.99080477 |
| 1.143411682 | -0.124167774 | 0.901182437 | 0.99080477 |
| 1.143411682 | -0.124167774 | 0.901182437 | 0.99080477 |
| 0.242553178 | 0.124144899 | 0.901200549 | 0.99080477 |
| 0.332358161 | 0.124106933 | 0.901230609 | 0.99080477 |
| 0.399451432 | 0.124104706 | 0.901232372 | 0.99080477 |
| 0.342663333 | 0.124101478 | 0.901234928 | 0.99080477 |
| 0.745728052 | -0.124095406 | 0.901239735 | 0.99080477 |
| 0.38527548 | -0.124079686 | 0.901252182 | 0.99080477 |
| 0.640210076 | 0.124065023 | 0.901263791 | 0.99080477 |
| 0.372350496 | -0.124051851 | 0.901274221 | 0.99080477 |
| 1.23181517 | 0.124030643 | 0.901291013 | 0.99080477 |
| 0.625322083 | 0.124012715 | 0.901305207 | 0.99080477 |

| | | | |
|---|---|---|---|
| 0.29932845 | 0.124010443 | 0.901307006 | 0.99080477 |
| 2.059747326 | 0.123968997 | 0.901339823 | 0.99080477 |
| 1.271426423 | -0.12395737 | 0.901349029 | 0.99080477 |
| 0.694629678 | 0.123927608 | 0.901372593 | 0.99080477 |
| 1.145280512 | -0.123839543 | 0.901442322 | 0.99080477 |
| 0.37632498 | 0.123834478 | 0.901446332 | 0.99080477 |
| 0.24838084 | -0.123823664 | 0.901454895 | 0.99080477 |
| 0.142547783 | -0.12373512 | 0.901525003 | 0.99080477 |
| 0.43585309 | 0.123730348 | 0.901528782 | 0.99080477 |
| 0.610885851 | -0.123705292 | 0.901548621 | 0.99080477 |
| 0.601987749 | -0.123666051 | 0.901579692 | 0.99080477 |
| 0.28990397 | 0.123633408 | 0.90160554 | 0.99080477 |
| 0.180147115 | -0.123625073 | 0.901612139 | 0.99080477 |
| 1.143538524 | 0.123623566 | 0.901613333 | 0.99080477 |
| 0.335881268 | -0.12354404 | 0.901676302 | 0.990841186 |
| 2.691119505 | -0.123495657 | 0.901714613 | 0.990841186 |
| 0.228792926 | -0.123434405 | 0.901763114 | 0.990841186 |
| 1.65879077 | 0.123409151 | 0.901783111 | 0.990841186 |
| 1.364790915 | 0.123400217 | 0.901790185 | 0.990841186 |
| 0.105354526 | 0.123397053 | 0.901792691 | 0.990841186 |
| 2.734801886 | -0.123282344 | 0.901883522 | 0.990868838 |
| 1.737687639 | 0.123270976 | 0.901892524 | 0.990868838 |
| 3.240349991 | 0.123270794 | 0.901892668 | 0.990868838 |
| 0.656236267 | 0.123217602 | 0.901934787 | 0.990868838 |
| 0.077916475 | -0.123122763 | 0.902009886 | 0.990868838 |
| 1.678755321 | -0.123108768 | 0.902020968 | 0.990868838 |
| 0.282782054 | -0.1231025 | 0.902025932 | 0.990868838 |
| 3.239410718 | 0.123097472 | 0.902029913 | 0.990868838 |
| 0.19576696 | 0.123045386 | 0.902071158 | 0.990868838 |
| 0.427241034 | -0.123019144 | 0.902091938 | 0.990868838 |
| 3.23170539 | -0.12297925 | 0.90212353 | 0.990868838 |
| 0.291865868 | -0.122920201 | 0.902170289 | 0.990868838 |
| 3.235644847 | 0.122878631 | 0.902203208 | 0.990868838 |
| 2.135889512 | 0.122856864 | 0.902220444 | 0.990868838 |
| 3.232908514 | -0.122816475 | 0.902252428 | 0.990868838 |
| 0.525094173 | 0.122811588 | 0.902256298 | 0.990868838 |
| 0.964722761 | -0.122807757 | 0.902259331 | 0.990868838 |
| 1.642496393 | -0.122734968 | 0.902316973 | 0.990868838 |
| 0.606745368 | 0.122647806 | 0.902385996 | 0.990868838 |
| 2.105544871 | -0.122636939 | 0.902394602 | 0.990868838 |
| 2.712041415 | -0.122627916 | 0.902401748 | 0.990868838 |
| 0.236604738 | -0.122610151 | 0.902415816 | 0.990868838 |
| 0.196618696 | 0.122595676 | 0.902427278 | 0.990868838 |
| 0.074337262 | -0.122579582 | 0.902440024 | 0.990868838 |
| 0.356954283 | -0.122546129 | 0.902466516 | 0.990868838 |

| | | | |
|---|---|---|---|
| 0.432621282 | 0.122537142 | 0.902473633 | 0.990868838 |
| 1.140297111 | 0.122534316 | 0.902475871 | 0.990868838 |
| 2.156125767 | 0.122500574 | 0.902502592 | 0.990871419 |
| 0.440124505 | 0.122461005 | 0.902533927 | 0.990879065 |
| 0.069979612 | -0.122384204 | 0.902594748 | 0.990917467 |
| 2.694353199 | 0.122322016 | 0.902643997 | 0.990917467 |
| 0.144874011 | -0.122304314 | 0.902658015 | 0.990917467 |
| 0.273376358 | -0.122293735 | 0.902666393 | 0.990917467 |
| 0.220273415 | -0.12225758 | 0.902695026 | 0.99091929 |
| 2.713429722 | -0.122230088 | 0.902716798 | 0.99091929 |
| 3.231329004 | 0.122143158 | 0.902785643 | 0.990953142 |
| 1.707457848 | -0.122100738 | 0.902819237 | 0.990953142 |
| 3.234534719 | -0.122081849 | 0.902834197 | 0.990953142 |
| 0.342475242 | 0.121986191 | 0.902909955 | 0.990953142 |
| 0.106761599 | -0.121979287 | 0.902915422 | 0.990953142 |
| 0.549281296 | -0.12195746 | 0.902932709 | 0.990953142 |
| 1.156625403 | -0.121928148 | 0.902955923 | 0.990953142 |
| 3.23546006 | -0.12192401 | 0.9029592 | 0.990953142 |
| 0.395220612 | -0.12191417 | 0.902966993 | 0.990953142 |
| 0.121920445 | -0.121864988 | 0.903005945 | 0.99095855 |
| 2.663452121 | 0.121821259 | 0.903040577 | 0.99095855 |
| 0.383597759 | 0.121815623 | 0.90304504 | 0.99095855 |
| 0.770775797 | 0.121784509 | 0.903069683 | 0.990958846 |
| 1.619325255 | 0.121652764 | 0.903174025 | 0.991004569 |
| 1.604401453 | -0.121641606 | 0.903182861 | 0.991004569 |
| 0.552245988 | 0.121639571 | 0.903184473 | 0.991004569 |
| 1.646296482 | -0.121524872 | 0.903275316 | 0.99106663 |
| 1.656403227 | 0.121506602 | 0.903289786 | 0.99106663 |
| 2.644622611 | -0.121471233 | 0.903317798 | 0.99107062 |
| 0.473800365 | -0.121362579 | 0.903403855 | 0.991138291 |
| 0.468499978 | -0.12130063 | 0.903452921 | 0.991144026 |
| 3.230574074 | -0.121294423 | 0.903457837 | 0.991144026 |
| 3.23622792 | 0.121218318 | 0.903518115 | 0.991158113 |
| 0.682820335 | -0.121145237 | 0.903575999 | 0.991158113 |
| 0.551035678 | 0.121130376 | 0.90358777 | 0.991158113 |
| 0.503071928 | -0.121090551 | 0.903619313 | 0.991158113 |
| 0.487150014 | -0.121084773 | 0.90362389 | 0.991158113 |
| 1.050138377 | -0.121033568 | 0.903664447 | 0.991158113 |
| 1.635623173 | -0.121032515 | 0.903665281 | 0.991158113 |
| 0.579288104 | 0.121010546 | 0.903682682 | 0.991158113 |
| 0.504400281 | -0.120995748 | 0.903694403 | 0.991158113 |
| 1.597542896 | 0.120876981 | 0.903788475 | 0.991158113 |
| 1.065454579 | 0.120865394 | 0.903797653 | 0.991158113 |
| 0.340330119 | -0.120860192 | 0.903801773 | 0.991158113 |
| 0.205139456 | 0.120845988 | 0.903813024 | 0.991158113 |

| | | | |
|---|---|---|---|
| 0.121165588 | -0.120827631 | 0.903827564 | 0.991158113 |
| 0.688130151 | 0.120816543 | 0.903836347 | 0.991158113 |
| 1.687418767 | 0.120779421 | 0.903865751 | 0.991163624 |
| 0.235880884 | -0.1207293 | 0.903905451 | 0.991180425 |
| 0.239779074 | -0.120637738 | 0.903977977 | 0.991211195 |
| 2.703378932 | 0.120632318 | 0.90398227 | 0.991211195 |
| 0.143065301 | -0.120565954 | 0.904034837 | 0.991211406 |
| 0.514071305 | 0.120555134 | 0.904043407 | 0.991211406 |
| 3.233360357 | 0.120539742 | 0.9040556 | 0.991211406 |
| 1.658856643 | -0.120386515 | 0.904176973 | 0.991293373 |
| 0.173865027 | 0.120383802 | 0.904179122 | 0.991293373 |
| 0.728951826 | -0.120330418 | 0.904221409 | 0.991305277 |
| 1.074966532 | -0.120242723 | 0.904290875 | 0.991305277 |
| 0.570213445 | -0.120240852 | 0.904292358 | 0.991305277 |
| 0.631869983 | 0.120113779 | 0.904393018 | 0.991305277 |
| 1.09498956 | -0.1200366 | 0.904454155 | 0.991305277 |
| 1.100525146 | 0.120027221 | 0.904461584 | 0.991305277 |
| 0.428177006 | -0.120023144 | 0.904464814 | 0.991305277 |
| 0.743843438 | -0.120014496 | 0.904471665 | 0.991305277 |
| 2.720761225 | -0.120013565 | 0.904472402 | 0.991305277 |
| 1.587151221 | -0.119991881 | 0.904489579 | 0.991305277 |
| 0.479363022 | -0.119989163 | 0.904491732 | 0.991305277 |
| 0.494426975 | 0.11998632 | 0.904493985 | 0.991305277 |
| 0.359650879 | 0.119969966 | 0.90450694 | 0.991305277 |
| 0.860945902 | 0.119916047 | 0.904549653 | 0.991307497 |
| 1.273790475 | -0.119838743 | 0.90461089 | 0.991307497 |
| 0.806202017 | -0.119806964 | 0.904636065 | 0.991307497 |
| 0.549477887 | -0.119792938 | 0.904647176 | 0.991307497 |
| 3.227774164 | 0.119747501 | 0.904683171 | 0.991307497 |
| 0.298109744 | 0.119672442 | 0.904742632 | 0.991307497 |
| 3.228641288 | -0.119640538 | 0.904767906 | 0.991307497 |
| 1.576844043 | -0.119631544 | 0.90477503 | 0.991307497 |
| 0.456497416 | 0.119618456 | 0.904785399 | 0.991307497 |
| 0.315418276 | -0.119549349 | 0.904840145 | 0.991307497 |
| 2.869134549 | -0.119547362 | 0.90484172 | 0.991307497 |
| 1.640377104 | 0.11951668 | 0.904866026 | 0.991307497 |
| 0.152881703 | -0.119465872 | 0.904906277 | 0.991307497 |
| 3.232460651 | -0.119417883 | 0.904944294 | 0.991307497 |
| 1.042714468 | 0.119380735 | 0.904973724 | 0.991307497 |
| 1.123727871 | 0.119364292 | 0.90498675 | 0.991307497 |
| 2.130110937 | 0.119362405 | 0.904988244 | 0.991307497 |
| 2.763625334 | 0.119335205 | 0.905009793 | 0.991307497 |
| 0.254730583 | 0.119264552 | 0.905065766 | 0.991307497 |
| 0.151831743 | -0.119212674 | 0.905106865 | 0.991307497 |
| 0.504166371 | 0.119178506 | 0.905133935 | 0.991307497 |

| | | | |
|---|---|---|---|
| 0.218979357 | 0.11914488 | 0.905160575 | 0.991307497 |
| 0.417819704 | 0.119129876 | 0.905172462 | 0.991307497 |
| 1.634988692 | 0.119105044 | 0.905192135 | 0.991307497 |
| 0.403795408 | 0.1190946 | 0.905200409 | 0.991307497 |
| 0.331116179 | -0.119085876 | 0.905207321 | 0.991307497 |
| 0.539451736 | -0.119073342 | 0.905217251 | 0.991307497 |
| 1.188542668 | 0.11906512 | 0.905223764 | 0.991307497 |
| 0.815175304 | 0.119000808 | 0.905274716 | 0.991307497 |
| 0.239347486 | -0.118994538 | 0.905279683 | 0.991307497 |
| 0.109478989 | -0.118994274 | 0.905279892 | 0.991307497 |
| 0.201750596 | -0.118921564 | 0.905337498 | 0.991307497 |
| 0.130031339 | 0.118845677 | 0.90539762 | 0.991307497 |
| 2.059780355 | 0.118780963 | 0.905448892 | 0.991307497 |
| 0.254299657 | -0.118760563 | 0.905465054 | 0.991307497 |
| 2.673438503 | -0.11875227 | 0.905471624 | 0.991307497 |
| 0.165538 | 0.118721288 | 0.90549617 | 0.991307497 |
| 0.168679494 | 0.118705844 | 0.905508406 | 0.991307497 |
| 0.210073337 | -0.118616179 | 0.905579447 | 0.991307497 |
| 0.125871481 | -0.118542742 | 0.905637631 | 0.991307497 |
| 1.610986758 | -0.118483327 | 0.905684705 | 0.991307497 |
| 0.540587894 | -0.118471947 | 0.905693722 | 0.991307497 |
| 0.735588498 | -0.118447286 | 0.90571326 | 0.991307497 |
| 3.234029953 | -0.118379119 | 0.90576727 | 0.991307497 |
| 0.439969007 | -0.11837098 | 0.905773719 | 0.991307497 |
| 1.161563794 | 0.118358167 | 0.905783871 | 0.991307497 |
| 3.235775028 | -0.118340459 | 0.905797901 | 0.991307497 |
| 0.250183872 | 0.118322594 | 0.905812056 | 0.991307497 |
| 1.287557244 | 0.118290194 | 0.905837727 | 0.991307497 |
| 1.612744696 | -0.118247728 | 0.905871374 | 0.991307497 |
| 0.20024495 | -0.118192023 | 0.90591551 | 0.991307497 |
| 0.234644901 | -0.118147161 | 0.905951056 | 0.991307497 |
| 2.663430852 | 0.118113657 | 0.905977603 | 0.991307497 |
| 0.487693115 | 0.118099867 | 0.905988529 | 0.991307497 |
| 0.252157221 | 0.118070188 | 0.906012045 | 0.991307497 |
| 0.438591774 | -0.11806574 | 0.906015569 | 0.991307497 |
| 1.043092933 | -0.118010781 | 0.906059116 | 0.991307497 |
| 1.562501647 | -0.118005804 | 0.906063059 | 0.991307497 |
| 1.268036707 | -0.117967366 | 0.906093516 | 0.991307497 |
| 3.228706677 | -0.117965497 | 0.906094997 | 0.991307497 |
| 0.43902269 | -0.117941525 | 0.90611399 | 0.991307497 |
| 2.698191725 | -0.117894584 | 0.906151184 | 0.991307497 |
| 0.494923305 | 0.117853005 | 0.90618413 | 0.991307497 |
| 2.166679211 | 0.117832933 | 0.906200035 | 0.991307497 |
| 0.30974853 | -0.117796923 | 0.906228568 | 0.991307497 |
| 0.689253088 | 0.117773557 | 0.906247082 | 0.991307497 |

| | | | |
|---|---|---|---|
| 0.425103822 | -0.117766687 | 0.906252526 | 0.991307497 |
| 0.256409237 | 0.117746365 | 0.906268628 | 0.991307497 |
| 0.412485132 | 0.117657174 | 0.906339301 | 0.991307497 |
| 1.64280235 | 0.117652018 | 0.906343387 | 0.991307497 |
| 1.727293874 | 0.117606127 | 0.90637975 | 0.991307497 |
| 0.61116122 | 0.117591665 | 0.90639121 | 0.991307497 |
| 0.296427236 | -0.117580045 | 0.906400417 | 0.991307497 |
| 0.142191528 | 0.117524464 | 0.906444459 | 0.991307497 |
| 3.231800703 | -0.117518412 | 0.906449254 | 0.991307497 |
| 2.698986262 | -0.117488898 | 0.906472642 | 0.991307497 |
| 0.364504232 | 0.117474457 | 0.906484084 | 0.991307497 |
| 3.232137196 | 0.117407166 | 0.906537405 | 0.991307497 |
| 0.31786468 | -0.117342464 | 0.906588676 | 0.991307497 |
| 2.724964741 | 0.117291642 | 0.906628948 | 0.991307497 |
| 0.32238866 | 0.117270446 | 0.906645744 | 0.991307497 |
| 0.32238866 | 0.117270446 | 0.906645744 | 0.991307497 |
| 0.441628744 | -0.117212187 | 0.90669191 | 0.991307497 |
| 1.115501781 | -0.117188444 | 0.906710725 | 0.991307497 |
| 0.547943022 | -0.117154099 | 0.90673794 | 0.991307497 |
| 0.238589371 | -0.117124429 | 0.906761451 | 0.991307497 |
| 0.136389682 | -0.117108563 | 0.906774024 | 0.991307497 |
| 1.645770533 | 0.117042935 | 0.90682603 | 0.991307497 |
| 0.683225108 | 0.117030187 | 0.906836132 | 0.991307497 |
| 2.701069428 | -0.117010095 | 0.906852054 | 0.991307497 |
| 3.226437731 | 0.116994098 | 0.906864731 | 0.991307497 |
| 0.671773444 | 0.116958676 | 0.9068928 | 0.991307497 |
| 0.234019335 | -0.116891935 | 0.90694569 | 0.991307497 |
| 2.723239885 | 0.116884211 | 0.90695181 | 0.991307497 |
| 0.299320198 | -0.116873601 | 0.906960218 | 0.991307497 |
| 1.180816845 | -0.116842265 | 0.906985051 | 0.991307497 |
| 2.31265094 | 0.116841217 | 0.906985881 | 0.991307497 |
| 0.145217129 | -0.116759903 | 0.907050319 | 0.991307497 |
| 0.481136959 | 0.116751516 | 0.907056965 | 0.991307497 |
| 0.481136959 | 0.116751516 | 0.907056965 | 0.991307497 |
| 0.481136959 | 0.116751516 | 0.907056965 | 0.991307497 |
| 0.481136959 | 0.116751516 | 0.907056965 | 0.991307497 |
| 3.228918699 | -0.116740807 | 0.907065452 | 0.991307497 |
| 2.703655547 | 0.116698361 | 0.907099089 | 0.991307497 |
| 3.236746312 | 0.116671512 | 0.907120366 | 0.991307497 |
| 0.510315117 | 0.116596393 | 0.907179896 | 0.991307497 |
| 2.705431397 | 0.116566335 | 0.907203717 | 0.991307497 |
| 2.114963317 | -0.116560965 | 0.907207973 | 0.991307497 |
| 1.571170161 | 0.116549085 | 0.907217387 | 0.991307497 |
| 0.740203027 | 0.116539714 | 0.907224814 | 0.991307497 |
| 0.684971739 | 0.116479956 | 0.907272171 | 0.991307497 |

| | | | |
|---|---|---|---|
| 0.131448664 | 0.116470923 | 0.907279329 | 0.991307497 |
| 0.368755242 | 0.116462838 | 0.907285737 | 0.991307497 |
| 2.091494894 | 0.116404702 | 0.907331809 | 0.991307497 |
| 0.607378319 | 0.116403959 | 0.907332398 | 0.991307497 |
| 1.113787938 | 0.116397858 | 0.907337233 | 0.991307497 |
| 2.683152275 | -0.116310838 | 0.907406196 | 0.991354291 |
| 0.436962592 | -0.116229476 | 0.907470677 | 0.991354291 |
| 0.432793902 | -0.116192417 | 0.907500046 | 0.991354291 |
| 0.160531752 | -0.116183152 | 0.907507389 | 0.991354291 |
| 0.178066114 | 0.116167486 | 0.907519805 | 0.991354291 |
| 0.464911687 | 0.116116335 | 0.907560343 | 0.991354291 |
| 0.753211636 | -0.116115972 | 0.90756063 | 0.991354291 |
| 2.068891879 | 0.116097684 | 0.907575125 | 0.991354291 |
| 0.682380529 | -0.116059416 | 0.907605453 | 0.991357226 |
| 2.146777594 | 0.116025355 | 0.907632447 | 0.991357226 |
| 0.255688401 | -0.116001995 | 0.90765096 | 0.991357226 |
| 0.526299693 | 0.115903199 | 0.90772926 | 0.991361649 |
| 0.294015251 | 0.115901412 | 0.907730677 | 0.991361649 |
| 0.29126688 | 0.115819142 | 0.90779588 | 0.991361649 |
| 0.166527285 | 0.115813392 | 0.907800437 | 0.991361649 |
| 1.587445052 | 0.115794442 | 0.907815455 | 0.991361649 |
| 0.391812157 | 0.115757583 | 0.907844668 | 0.991361649 |
| 0.577288976 | 0.115754583 | 0.907847046 | 0.991361649 |
| 1.07680221 | -0.115718047 | 0.907876003 | 0.991361649 |
| 2.13226036 | -0.115681285 | 0.907905139 | 0.991361649 |
| 2.824907372 | 0.115680009 | 0.90790615 | 0.991361649 |
| 0.287360426 | 0.115602193 | 0.907967825 | 0.991361649 |
| 0.124949033 | 0.11558714 | 0.907979756 | 0.991361649 |
| 0.201835201 | 0.115523157 | 0.908030467 | 0.991361649 |
| 0.252474639 | 0.115522074 | 0.908031325 | 0.991361649 |
| 1.073277795 | -0.115521523 | 0.908031762 | 0.991361649 |
| 0.185436384 | -0.115499919 | 0.908048885 | 0.991361649 |
| 1.26842939 | -0.115473883 | 0.90806952 | 0.991361649 |
| 0.256082767 | 0.115378684 | 0.908144974 | 0.991383504 |
| 1.256877207 | 0.11533974 | 0.908175841 | 0.991383504 |
| 1.680167244 | 0.115335085 | 0.90817953 | 0.991383504 |
| 0.306299057 | -0.115277372 | 0.908225273 | 0.991383504 |
| 1.149074921 | -0.11525981 | 0.908239193 | 0.991383504 |
| 1.149074921 | -0.11525981 | 0.908239193 | 0.991383504 |
| 0.257268569 | -0.115215194 | 0.908274556 | 0.991383504 |
| 0.364902096 | -0.115202514 | 0.908284606 | 0.991383504 |
| 1.574285924 | -0.115167919 | 0.908312026 | 0.991386818 |
| 0.79304285 | -0.11504941 | 0.908405958 | 0.991442833 |
| 1.198166574 | 0.11504164 | 0.908412117 | 0.991442833 |
| 2.118598293 | 0.114984689 | 0.908457258 | 0.991465486 |

| | | | |
|---|---|---|---|
| 3.233260446 | -0.1148723 | 0.908546341 | 0.991476257 |
| 0.198115436 | -0.114865012 | 0.908552118 | 0.991476257 |
| 2.647124929 | -0.114858954 | 0.90855692 | 0.991476257 |
| 0.255406781 | 0.114780718 | 0.908618933 | 0.991476257 |
| 1.698543887 | 0.114743449 | 0.908648474 | 0.991476257 |
| 0.135847921 | -0.114726516 | 0.908661896 | 0.991476257 |
| 0.628949454 | 0.114721465 | 0.9086659 | 0.991476257 |
| 0.730871321 | -0.114698008 | 0.908684493 | 0.991476257 |
| 1.654758534 | 0.114678079 | 0.908700289 | 0.991476257 |
| 0.264348881 | -0.114642786 | 0.908728265 | 0.991476257 |
| 0.120958889 | 0.114633821 | 0.908735371 | 0.991476257 |
| 0.660550607 | 0.114577951 | 0.908779657 | 0.991497969 |
| 0.595220886 | -0.11450289 | 0.908839155 | 0.991514879 |
| 0.202400545 | 0.114496867 | 0.90884393 | 0.991514879 |
| 0.378291938 | 0.114432438 | 0.908895001 | 0.991523672 |
| 0.895854539 | -0.114390549 | 0.908928206 | 0.991523672 |
| 0.459119486 | 0.114367576 | 0.908946416 | 0.991523672 |
| 0.543861154 | 0.114363638 | 0.908949538 | 0.991523672 |
| 0.410281863 | -0.114231926 | 0.909053944 | 0.991537508 |
| 1.303663196 | -0.114185471 | 0.909090769 | 0.991537508 |
| 1.066402975 | 0.114176207 | 0.909098112 | 0.991537508 |
| 0.724956552 | -0.114168851 | 0.909103944 | 0.991537508 |
| 1.636365016 | -0.114065577 | 0.90918581 | 0.991537508 |
| 3.23505473 | -0.114047147 | 0.909200419 | 0.991537508 |
| 0.377136946 | 0.114045707 | 0.909201561 | 0.991537508 |
| 0.284279686 | -0.114039283 | 0.909206653 | 0.991537508 |
| 0.217110811 | 0.114019199 | 0.909222574 | 0.991537508 |
| 1.712123153 | 0.11394318 | 0.909282836 | 0.991537508 |
| 0.172102869 | -0.113913983 | 0.909305981 | 0.991537508 |
| 0.474933757 | -0.113856479 | 0.909351566 | 0.991537508 |
| 0.449632726 | 0.113831665 | 0.909371237 | 0.991537508 |
| 0.342000175 | -0.113772425 | 0.909418198 | 0.991537508 |
| 0.179789812 | -0.113771193 | 0.909419175 | 0.991537508 |
| 0.473555541 | 0.113767033 | 0.909422473 | 0.991537508 |
| 1.77096165 | -0.11376104 | 0.909427224 | 0.991537508 |
| 2.71482697 | 0.113742296 | 0.909442082 | 0.991537508 |
| 0.662114038 | -0.113635337 | 0.909526874 | 0.991537508 |
| 3.231164928 | -0.113602289 | 0.909553073 | 0.991537508 |
| 0.236971561 | 0.113569321 | 0.909579208 | 0.991537508 |
| 1.611054446 | 0.113561705 | 0.909585246 | 0.991537508 |
| 1.611054446 | 0.113561705 | 0.909585246 | 0.991537508 |
| 1.611054446 | 0.113561705 | 0.909585246 | 0.991537508 |
| 0.241527329 | 0.113551733 | 0.909593151 | 0.991537508 |
| 2.724556514 | 0.113533735 | 0.90960742 | 0.991537508 |
| 2.675145705 | -0.11351701 | 0.909620678 | 0.991537508 |

| | | | |
|---|---|---|---|
| 0.368376916 | 0.113390258 | 0.909721163 | 0.991550393 |
| 0.779266091 | 0.113387801 | 0.909723111 | 0.991550393 |
| 0.218057221 | -0.113349705 | 0.909753312 | 0.991550393 |
| 0.548427892 | 0.113337582 | 0.909762923 | 0.991550393 |
| 0.357482408 | 0.113328963 | 0.909769756 | 0.991550393 |
| 1.069985913 | -0.113311857 | 0.909783317 | 0.991550393 |
| 1.574151455 | -0.113257437 | 0.90982646 | 0.991550393 |
| 1.187323872 | -0.113223286 | 0.909853535 | 0.991550393 |
| 2.070593184 | -0.113210881 | 0.90986337 | 0.991550393 |
| 0.832332922 | 0.1131064 | 0.909946201 | 0.991550393 |
| 0.194202758 | -0.113097648 | 0.90995314 | 0.991550393 |
| 0.370316736 | 0.113044328 | 0.909995412 | 0.991550393 |
| 3.236273102 | -0.11303666 | 0.910001491 | 0.991550393 |
| 3.237960866 | 0.113027794 | 0.91000852 | 0.991550393 |
| 0.148145163 | -0.113026735 | 0.910009359 | 0.991550393 |
| 0.475738271 | -0.112997127 | 0.910032833 | 0.991550393 |
| 0.416076478 | -0.112902752 | 0.910107654 | 0.991550393 |
| 1.06377854 | -0.112875297 | 0.910129421 | 0.991550393 |
| 0.365921531 | -0.112858773 | 0.910142522 | 0.991550393 |
| 0.107213873 | -0.112707929 | 0.910262115 | 0.991550393 |
| 0.289222224 | 0.112704137 | 0.910265121 | 0.991550393 |
| 3.233803368 | 0.112646148 | 0.910311097 | 0.991550393 |
| 1.094498149 | 0.112626308 | 0.910326827 | 0.991550393 |
| 0.8146884 | -0.112548599 | 0.910388438 | 0.991550393 |
| 0.714876786 | -0.112492318 | 0.910433061 | 0.991550393 |
| 1.171100487 | -0.11248764 | 0.910436769 | 0.991550393 |
| 3.238371095 | -0.112465204 | 0.910454558 | 0.991550393 |
| 3.22793812 | 0.112457091 | 0.91046099 | 0.991550393 |
| 0.271845341 | 0.112445829 | 0.910469919 | 0.991550393 |
| 1.152515738 | 0.11243928 | 0.910475112 | 0.991550393 |
| 2.063187708 | 0.112430209 | 0.910482304 | 0.991550393 |
| 0.193749189 | 0.112402225 | 0.910504491 | 0.991550393 |
| 2.741432103 | 0.112384418 | 0.91051861 | 0.991550393 |
| 0.356670671 | -0.112338532 | 0.910554991 | 0.991550393 |
| 2.163193064 | 0.112337718 | 0.910555636 | 0.991550393 |
| 0.557743628 | -0.112311594 | 0.910576349 | 0.991550393 |
| 1.592373006 | -0.1122809 | 0.910600685 | 0.991550393 |
| 2.70670123 | -0.112271132 | 0.91060843 | 0.991550393 |
| 1.622191257 | 0.112217993 | 0.910650563 | 0.991550393 |
| 2.721582428 | -0.112214938 | 0.910652985 | 0.991550393 |
| 0.569937844 | -0.11221042 | 0.910656568 | 0.991550393 |
| 1.610825933 | 0.112210157 | 0.910656776 | 0.991550393 |
| 0.083550238 | 0.112172191 | 0.910686879 | 0.991556615 |
| 0.747409911 | 0.112127167 | 0.910722577 | 0.99156893 |
| 0.182269685 | 0.11205457 | 0.910780138 | 0.99158539 |

| | | | |
|---|---|---|---|
| 1.035790438 | 0.112046582 | 0.910786472 | 0.99158539 |
| 2.68912481 | -0.111982465 | 0.91083731 | 0.991610174 |
| 0.158392645 | 0.111954073 | 0.910859822 | 0.991610174 |
| 0.40784542 | -0.111900053 | 0.910902655 | 0.991610174 |
| 3.234712473 | -0.11184579 | 0.91094568 | 0.991610174 |
| 3.236467816 | 0.11183872 | 0.910951286 | 0.991610174 |
| 0.329741352 | 0.111810589 | 0.910973591 | 0.991610174 |
| 0.419964206 | -0.111781162 | 0.910996924 | 0.991610174 |
| 2.136606599 | 0.111715295 | 0.911049152 | 0.991610174 |
| 0.242994887 | 0.111712286 | 0.911051538 | 0.991610174 |
| 1.587960373 | -0.111709617 | 0.911053654 | 0.991610174 |
| 0.371872684 | -0.111679523 | 0.911077516 | 0.991610174 |
| 0.626580573 | -0.111618447 | 0.911125945 | 0.991610284 |
| 0.449722733 | 0.111615365 | 0.911128388 | 0.991610284 |
| 0.523029146 | -0.111576396 | 0.911159288 | 0.991610284 |
| 0.691022014 | -0.11153207 | 0.911194436 | 0.991610284 |
| 0.567563673 | 0.111498222 | 0.911221275 | 0.991610284 |
| 0.399892687 | 0.111483817 | 0.911232698 | 0.991610284 |
| 0.173752392 | 0.111418563 | 0.91128444 | 0.991610284 |
| 2.107278394 | 0.111281672 | 0.911392989 | 0.991610284 |
| 1.142206076 | 0.111280745 | 0.911393724 | 0.991610284 |
| 2.150134284 | 0.111247378 | 0.911420182 | 0.991610284 |
| 2.81810325 | 0.111242759 | 0.911423845 | 0.991610284 |
| 1.664727965 | -0.111230214 | 0.911433793 | 0.991610284 |
| 1.664727965 | -0.111230214 | 0.911433793 | 0.991610284 |
| 2.65414292 | -0.111217667 | 0.911443742 | 0.991610284 |
| 1.611392221 | 0.111206047 | 0.911452956 | 0.991610284 |
| 0.335688689 | -0.111159541 | 0.911489834 | 0.991610284 |
| 2.670375702 | -0.111008661 | 0.911609479 | 0.991610284 |
| 2.057367522 | -0.111004781 | 0.911612556 | 0.991610284 |
| 0.583520564 | -0.110992193 | 0.911622538 | 0.991610284 |
| 0.294919335 | -0.110990667 | 0.911623748 | 0.991610284 |
| 0.697707928 | 0.110965203 | 0.91164394 | 0.991610284 |
| 2.107882463 | -0.11096322 | 0.911645513 | 0.991610284 |
| 0.59514136 | -0.110940304 | 0.911663685 | 0.991610284 |
| 2.673823279 | -0.110914952 | 0.911683789 | 0.991610284 |
| 0.337556615 | 0.110910469 | 0.911687343 | 0.991610284 |
| 1.073353598 | 0.110870278 | 0.911719215 | 0.991618422 |
| 0.198759195 | 0.11082405 | 0.911755874 | 0.991631766 |
| 1.050971075 | -0.110754362 | 0.911811137 | 0.991665343 |
| 0.250169634 | 0.110713207 | 0.911843773 | 0.991674311 |
| 1.25734495 | 0.1106645 | 0.911882398 | 0.991689791 |
| 1.184174288 | 0.11062995 | 0.911909797 | 0.991693062 |
| 0.355920961 | -0.110536191 | 0.911984149 | 0.991711885 |
| 2.795149923 | -0.110504888 | 0.912008974 | 0.991711885 |

| | | | |
|---|---|---|---|
| 0.169809753 | 0.110486413 | 0.912023625 | 0.991711885 |
| 0.325935261 | -0.110485093 | 0.912024672 | 0.991711885 |
| 3.23535837 | 0.110389385 | 0.912100572 | 0.991726536 |
| 0.353636819 | 0.110379581 | 0.912108347 | 0.991726536 |
| 2.757044515 | 0.110317534 | 0.912157552 | 0.991726536 |
| 0.262769235 | 0.110303821 | 0.912168427 | 0.991726536 |
| 2.742889825 | 0.110286036 | 0.912182531 | 0.991726536 |
| 0.566095963 | 0.110253776 | 0.912208115 | 0.991726536 |
| 2.72725298 | -0.110228833 | 0.912227896 | 0.991726536 |
| 0.708964818 | -0.110211461 | 0.912241673 | 0.991726536 |
| 0.370076188 | -0.110191287 | 0.912257672 | 0.991726536 |
| 0.241657803 | -0.110155595 | 0.912285978 | 0.991730791 |
| 2.6790612 | 0.110044418 | 0.912374148 | 0.9917311 |
| 0.59299478 | 0.109956754 | 0.912443672 | 0.9917311 |
| 0.690913879 | -0.109954317 | 0.912445605 | 0.9917311 |
| 0.230390942 | 0.109953248 | 0.912446452 | 0.9917311 |
| 0.382125239 | -0.109924698 | 0.912469095 | 0.9917311 |
| 0.117632556 | -0.109915443 | 0.912476435 | 0.9917311 |
| 0.443222161 | -0.109876893 | 0.912507008 | 0.9917311 |
| 0.240564439 | 0.109867065 | 0.912514803 | 0.9917311 |
| 0.198546149 | -0.109779068 | 0.912584592 | 0.9917311 |
| 0.5697555 | -0.109748113 | 0.912609142 | 0.9917311 |
| 0.309635848 | -0.10972253 | 0.912629432 | 0.9917311 |
| 0.409585026 | 0.109721383 | 0.912630342 | 0.9917311 |
| 0.584365268 | 0.10970159 | 0.912646039 | 0.9917311 |
| 3.240889307 | -0.109653949 | 0.912683823 | 0.9917311 |
| 1.636596137 | -0.109653078 | 0.912684514 | 0.9917311 |
| 1.235024747 | 0.109649713 | 0.912687183 | 0.9917311 |
| 0.165080462 | 0.109632383 | 0.912700927 | 0.9917311 |
| 1.101657464 | 0.109508936 | 0.912798835 | 0.991793075 |
| 2.716724097 | -0.109437862 | 0.912855204 | 0.991793075 |
| 0.480746633 | -0.109432822 | 0.912859202 | 0.991793075 |
| 1.100235738 | 0.109375788 | 0.912904437 | 0.991793075 |
| 1.201360858 | -0.109373578 | 0.91290619 | 0.991793075 |
| 0.076345138 | -0.109332792 | 0.912938538 | 0.991793075 |
| 3.229685662 | -0.109328236 | 0.912942152 | 0.991793075 |
| 0.163941318 | -0.109314417 | 0.912953112 | 0.991793075 |
| 1.559564277 | -0.10911218 | 0.913113514 | 0.99191585 |
| 0.293579517 | -0.109072766 | 0.913144776 | 0.99191585 |
| 1.187908065 | 0.108982681 | 0.913216227 | 0.99191585 |
| 1.130216631 | -0.108891256 | 0.913288742 | 0.99191585 |
| 1.277577138 | 0.108848773 | 0.913322438 | 0.99191585 |
| 0.134384803 | 0.108842818 | 0.913327161 | 0.99191585 |
| 1.363563853 | 0.108819091 | 0.913345981 | 0.99191585 |
| 1.144898761 | 0.108716451 | 0.913427393 | 0.99191585 |

| | | | |
|---|---|---|---|
| 1.663016153 | 0.108694108 | 0.913445115 | 0.99191585 |
| 0.393934937 | 0.108669498 | 0.913464636 | 0.99191585 |
| 2.137561411 | 0.10857605 | 0.913538758 | 0.99191585 |
| 1.548729228 | -0.108573274 | 0.91354096 | 0.99191585 |
| 0.157440046 | 0.10853882 | 0.913568289 | 0.99191585 |
| 0.087435086 | 0.108498549 | 0.913600231 | 0.99191585 |
| 3.227327381 | -0.108441488 | 0.913645492 | 0.99191585 |
| 1.610327861 | -0.108420719 | 0.913661967 | 0.99191585 |
| 0.374641365 | -0.108399852 | 0.913678519 | 0.99191585 |
| 0.224405845 | 0.108390676 | 0.913685797 | 0.99191585 |
| 0.101741445 | -0.108375111 | 0.913698143 | 0.99191585 |
| 2.69318343 | 0.108358008 | 0.91371171 | 0.99191585 |
| 0.30185393 | 0.108313532 | 0.913746989 | 0.99191585 |
| 0.279629241 | -0.108311745 | 0.913748406 | 0.99191585 |
| 3.230796445 | -0.108300138 | 0.913757613 | 0.99191585 |
| 0.067355764 | -0.108286154 | 0.913768706 | 0.99191585 |
| 0.136198232 | 0.108251381 | 0.913796288 | 0.99191585 |
| 0.764658907 | -0.108244646 | 0.91380163 | 0.99191585 |
| 0.651496678 | 0.108234581 | 0.913809614 | 0.99191585 |
| 0.35462113 | -0.108234273 | 0.913809859 | 0.99191585 |
| 0.344375566 | -0.108217461 | 0.913823194 | 0.99191585 |
| 0.166331063 | 0.108203051 | 0.913834625 | 0.99191585 |
| 1.657256694 | 0.10815064 | 0.913876198 | 0.99191585 |
| 0.784674826 | 0.108115793 | 0.91390384 | 0.99191585 |
| 1.156218649 | -0.108095427 | 0.913919996 | 0.99191585 |
| 0.283036908 | 0.108022737 | 0.913977656 | 0.99191585 |
| 0.138823548 | 0.108011517 | 0.913986557 | 0.99191585 |
| 2.157056096 | 0.108010152 | 0.913987639 | 0.99191585 |
| 1.079101773 | 0.107995764 | 0.913999053 | 0.99191585 |
| 1.575441759 | 0.107982451 | 0.914009613 | 0.99191585 |
| 3.234529441 | -0.10797239 | 0.914017594 | 0.99191585 |
| 0.550569934 | 0.10789401 | 0.914079768 | 0.991943096 |
| 1.642676635 | -0.107879228 | 0.914091495 | 0.991943096 |
| 0.371661638 | 0.107844966 | 0.914118673 | 0.991946115 |
| 0.13010726 | 0.107772621 | 0.914176062 | 0.991981913 |
| 2.688048485 | 0.107696402 | 0.914236524 | 0.992021046 |
| 0.304156925 | -0.107615786 | 0.914300474 | 0.992057591 |
| 1.125329493 | -0.107489592 | 0.914400582 | 0.992057591 |
| 2.776012307 | -0.107455533 | 0.9144276 | 0.992057591 |
| 0.458129993 | 0.107451149 | 0.914431078 | 0.992057591 |
| 1.702638355 | -0.107449983 | 0.914432003 | 0.992057591 |
| 0.267478077 | -0.107443995 | 0.914436753 | 0.992057591 |
| 0.146982981 | 0.107410442 | 0.914463371 | 0.992057591 |
| 2.133681031 | -0.10740788 | 0.914465404 | 0.992057591 |
| 2.684382344 | -0.107313887 | 0.914539968 | 0.992077589 |

| | | | |
|---|---|---|---|
| 3.227935588 | -0.107308425 | 0.914544301 | 0.992077589 |
| 0.184322522 | 0.107292368 | 0.914557039 | 0.992077589 |
| 0.436392295 | -0.107237817 | 0.914600315 | 0.992098063 |
| 0.129257594 | -0.107013359 | 0.914778382 | 0.992100286 |
| 0.40400977 | 0.10701006 | 0.914780998 | 0.992100286 |
| 2.12151946 | -0.106974056 | 0.914809562 | 0.992100286 |
| 0.450494407 | -0.106871526 | 0.914890902 | 0.992100286 |
| 0.201031408 | 0.10680934 | 0.914940237 | 0.992100286 |
| 1.531318519 | 0.106804297 | 0.914944238 | 0.992100286 |
| 0.806000296 | -0.106761385 | 0.914978282 | 0.992100286 |
| 0.413797808 | 0.106748251 | 0.914988702 | 0.992100286 |
| 0.134218239 | -0.106743959 | 0.914992107 | 0.992100286 |
| 0.522566084 | 0.106711159 | 0.91501813 | 0.992100286 |
| 0.406459744 | 0.10670219 | 0.915025245 | 0.992100286 |
| 0.189520143 | 0.106665699 | 0.915054195 | 0.992100286 |
| 0.208618556 | -0.106663796 | 0.915055705 | 0.992100286 |
| 2.736531928 | -0.106647185 | 0.915068884 | 0.992100286 |
| 1.296959064 | 0.106638583 | 0.915075708 | 0.992100286 |
| 0.068887682 | 0.106582714 | 0.915120033 | 0.992100286 |
| 0.607867916 | 0.106576896 | 0.915124648 | 0.992100286 |
| 0.489392374 | 0.106572899 | 0.91512782 | 0.992100286 |
| 0.407631432 | 0.106568406 | 0.915131384 | 0.992100286 |
| 0.196016863 | -0.106547602 | 0.91514789 | 0.992100286 |
| 0.332132936 | 0.106503049 | 0.915183236 | 0.992100286 |
| 0.321851591 | -0.106408907 | 0.915257927 | 0.992100286 |
| 2.740515414 | -0.106394938 | 0.915269009 | 0.992100286 |
| 1.088683736 | 0.106386552 | 0.915275662 | 0.992100286 |
| 0.480993667 | -0.106324091 | 0.915325218 | 0.992100286 |
| 1.106416783 | 0.106300489 | 0.915343944 | 0.992100286 |
| 1.082037767 | 0.106295823 | 0.915347645 | 0.992100286 |
| 2.675845549 | 0.106265134 | 0.915371994 | 0.992100286 |
| 0.140961867 | -0.106216295 | 0.915410743 | 0.992100286 |
| 0.403813879 | 0.106141746 | 0.91546989 | 0.992100286 |
| 0.796783525 | -0.106125977 | 0.915482401 | 0.992100286 |
| 0.86554481 | -0.106094017 | 0.915507758 | 0.992100286 |
| 0.263661747 | -0.106092622 | 0.915508865 | 0.992100286 |
| 1.608288813 | -0.106054268 | 0.915539295 | 0.992100286 |
| 0.371179098 | 0.106046974 | 0.915545082 | 0.992100286 |
| 0.480854952 | -0.105996374 | 0.915585229 | 0.992100286 |
| 2.08839474 | 0.105906455 | 0.915656573 | 0.992100286 |
| 0.076691923 | 0.10587936 | 0.91567807 | 0.992100286 |
| 0.671836506 | -0.105855293 | 0.915697166 | 0.992100286 |
| 2.756693355 | 0.10585033 | 0.915701104 | 0.992100286 |
| 0.639010869 | -0.105849921 | 0.915701428 | 0.992100286 |
| 1.934749753 | 0.105841814 | 0.91570786 | 0.992100286 |

| | | | |
|---|---|---|---|
| 0.443642868 | 0.105835022 | 0.915713249 | 0.992100286 |
| 2.676454374 | 0.10579832 | 0.91574237 | 0.992100286 |
| 0.574535223 | -0.10574448 | 0.915785089 | 0.992100286 |
| 0.130250893 | -0.105710006 | 0.915812441 | 0.992100286 |
| 2.664999311 | -0.105599396 | 0.915900204 | 0.992100286 |
| 0.307169017 | -0.10558923 | 0.91590827 | 0.992100286 |
| 2.129366136 | -0.105573577 | 0.91592069 | 0.992100286 |
| 1.562733835 | 0.105538122 | 0.915948822 | 0.992100286 |
| 2.785002485 | -0.105533165 | 0.915952755 | 0.992100286 |
| 2.728158035 | -0.105441577 | 0.916025426 | 0.992100286 |
| 1.117365175 | 0.105437357 | 0.916028775 | 0.992100286 |
| 0.215516486 | -0.105407958 | 0.916052102 | 0.992100286 |
| 1.49925575 | 0.105391842 | 0.916064889 | 0.992100286 |
| 1.186869569 | -0.105369431 | 0.916082672 | 0.992100286 |
| 0.528185285 | 0.105288621 | 0.916146792 | 0.992100286 |
| 2.062454058 | 0.105239755 | 0.916185566 | 0.992100286 |
| 3.235725923 | 0.105220462 | 0.916200875 | 0.992100286 |
| 1.359723141 | -0.105185615 | 0.916228525 | 0.992100286 |
| 3.229766311 | -0.105084459 | 0.916308791 | 0.992100286 |
| 1.266838043 | -0.1050829 | 0.916310028 | 0.992100286 |
| 0.84637617 | 0.105055225 | 0.916331988 | 0.992100286 |
| 2.740762627 | 0.10501357 | 0.916365041 | 0.992100286 |
| 1.954043929 | -0.105005376 | 0.916371543 | 0.992100286 |
| 0.583893631 | 0.105003867 | 0.91637274 | 0.992100286 |
| 0.119925704 | -0.104987407 | 0.916385802 | 0.992100286 |
| 0.796523705 | 0.104929724 | 0.916431573 | 0.992100286 |
| 1.091126754 | 0.104886765 | 0.916465661 | 0.992100286 |
| 2.118248194 | 0.10488065 | 0.916470513 | 0.992100286 |
| 1.674834406 | -0.104875874 | 0.916474303 | 0.992100286 |
| 1.655340388 | -0.10487139 | 0.916477861 | 0.992100286 |
| 0.354710969 | 0.10486744 | 0.916480996 | 0.992100286 |
| 3.237085317 | 0.104858627 | 0.916487989 | 0.992100286 |
| 2.663932603 | -0.104855527 | 0.916490448 | 0.992100286 |
| 0.181650653 | -0.104840468 | 0.916502398 | 0.992100286 |
| 0.736814543 | -0.104814871 | 0.91652271 | 0.992100286 |
| 1.702455783 | 0.104799005 | 0.9165353 | 0.992100286 |
| 3.234458045 | -0.104797532 | 0.916536469 | 0.992100286 |
| 3.232499377 | 0.104774867 | 0.916554453 | 0.992100286 |
| 0.80736542 | -0.104718851 | 0.916598903 | 0.992121987 |
| 2.099143271 | -0.104590878 | 0.916700453 | 0.9921629 |
| 0.52797207 | 0.10458136 | 0.916708006 | 0.9921629 |
| 0.190008897 | -0.104547778 | 0.916734654 | 0.9921629 |
| 0.776214536 | 0.104526854 | 0.916751258 | 0.9921629 |
| 0.725971775 | -0.104498152 | 0.916774035 | 0.9921629 |
| 1.144493907 | -0.104486706 | 0.916783118 | 0.9921629 |

| | | | |
|---|---|---|---|
| 3.230402915 | -0.104376595 | 0.916870496 | 0.992194244 |
| 0.156068909 | -0.104347491 | 0.916893591 | 0.992194244 |
| 0.209721369 | 0.104343486 | 0.91689677 | 0.992194244 |
| 2.696681295 | -0.1043272 | 0.916909693 | 0.992194244 |
| 0.658176979 | 0.10425057 | 0.916970503 | 0.992196859 |
| 2.76263619 | 0.10420498 | 0.917006682 | 0.992196859 |
| 0.845334123 | 0.104162673 | 0.917040255 | 0.992196859 |
| 0.599517808 | -0.104150817 | 0.917049664 | 0.992196859 |
| 3.233133638 | -0.104136628 | 0.917060924 | 0.992196859 |
| 1.035605488 | 0.104118506 | 0.917075305 | 0.992196859 |
| 1.589867835 | 0.104105714 | 0.917085457 | 0.992196859 |
| 2.075837129 | 0.104047418 | 0.917131719 | 0.992196859 |
| 0.228944326 | -0.104014897 | 0.917157526 | 0.992196859 |
| 2.139175778 | -0.103972566 | 0.91719112 | 0.992196859 |
| 0.305297425 | 0.103886574 | 0.917259362 | 0.992196859 |
| 0.256068932 | 0.103847628 | 0.917290269 | 0.992196859 |
| 2.68509377 | 0.103830608 | 0.917303776 | 0.992196859 |
| 1.576782304 | -0.103819376 | 0.91731269 | 0.992196859 |
| 0.938424247 | 0.103773563 | 0.917349047 | 0.992196859 |
| 0.413193106 | 0.103737981 | 0.917377285 | 0.992196859 |
| 0.408981979 | -0.103732489 | 0.917381643 | 0.992196859 |
| 1.533034215 | 0.103719519 | 0.917391936 | 0.992196859 |
| 0.667020728 | -0.10365818 | 0.917440615 | 0.992196859 |
| 0.167790604 | -0.103621465 | 0.917469753 | 0.992196859 |
| 0.474537385 | -0.103603983 | 0.917483626 | 0.992196859 |
| 2.738466194 | -0.103583137 | 0.91750017 | 0.992196859 |
| 0.151852987 | 0.10354044 | 0.917534056 | 0.992196859 |
| 1.56728539 | -0.103505562 | 0.917561735 | 0.992196859 |
| 1.63873377 | -0.103464337 | 0.917594452 | 0.992196859 |
| 1.059485251 | -0.103449202 | 0.917606464 | 0.992196859 |
| 0.434070139 | 0.103428729 | 0.917622712 | 0.992196859 |
| 0.072693649 | 0.10340244 | 0.917643575 | 0.992196859 |
| 0.447890363 | -0.103345539 | 0.917688734 | 0.992196859 |
| 3.234426021 | -0.103297256 | 0.917727054 | 0.992196859 |
| 0.348059103 | -0.103294214 | 0.917729468 | 0.992196859 |
| 0.624171112 | -0.103291045 | 0.917731983 | 0.992196859 |
| 0.280429516 | 0.10328959 | 0.917733137 | 0.992196859 |
| 2.717505314 | -0.103275539 | 0.917744289 | 0.992196859 |
| 3.231489827 | -0.103238874 | 0.917773388 | 0.992196859 |
| 3.242827128 | 0.103217141 | 0.917790636 | 0.992196859 |
| 0.737059674 | -0.103043179 | 0.917928701 | 0.992252791 |
| 1.055504688 | 0.102997795 | 0.917964721 | 0.992252791 |
| 0.629678308 | 0.10298103 | 0.917978027 | 0.992252791 |
| 0.172181735 | -0.102932374 | 0.918016644 | 0.992252791 |
| 0.204702904 | -0.102918504 | 0.918027652 | 0.992252791 |

| | | | |
|---|---|---|---|
| 0.506764395 | -0.102855461 | 0.918077687 | 0.992252791 |
| 1.634847179 | 0.102812412 | 0.918111854 | 0.992252791 |
| 0.209879382 | 0.102806151 | 0.918116823 | 0.992252791 |
| 2.720752411 | 0.102793765 | 0.918126654 | 0.992252791 |
| 0.373240036 | 0.102770292 | 0.918145284 | 0.992252791 |
| 1.710675842 | 0.102761257 | 0.918152455 | 0.992252791 |
| 2.079150938 | 0.102755868 | 0.918156732 | 0.992252791 |
| 0.252077579 | -0.102752209 | 0.918159636 | 0.992252791 |
| 0.211015939 | 0.102716065 | 0.918188323 | 0.992257418 |
| 2.093418223 | 0.102676724 | 0.918219548 | 0.992259656 |
| 0.670967893 | -0.102621537 | 0.918263349 | 0.992259656 |
| 0.387609155 | 0.102593652 | 0.918285481 | 0.992259656 |
| 0.165582004 | 0.102590461 | 0.918288014 | 0.992259656 |
| 0.593617246 | 0.102510757 | 0.918351275 | 0.992294461 |
| 0.495331839 | -0.102467763 | 0.918385399 | 0.992294461 |
| 0.150634112 | -0.102457631 | 0.918393442 | 0.992294461 |
| 0.602687637 | -0.102412916 | 0.918428932 | 0.992303947 |
| 0.611492011 | -0.10238507 | 0.918451034 | 0.992303947 |
| 0.570064736 | 0.102111542 | 0.91866814 | 0.992425616 |
| 0.449715637 | -0.101980444 | 0.918772198 | 0.992425616 |
| 0.400051255 | -0.101945499 | 0.918799935 | 0.992425616 |
| 0.819943421 | 0.101898787 | 0.918837013 | 0.992425616 |
| 0.47352215 | 0.101867493 | 0.918861853 | 0.992425616 |
| 2.114305913 | 0.101853686 | 0.918872812 | 0.992425616 |
| 1.162961767 | 0.101824347 | 0.9188961 | 0.992425616 |
| 3.230299678 | -0.101764345 | 0.918943727 | 0.992425616 |
| 2.723627199 | 0.101759678 | 0.918947432 | 0.992425616 |
| 3.234274815 | -0.101718461 | 0.918980148 | 0.992425616 |
| 0.192848936 | 0.101706125 | 0.918989941 | 0.992425616 |
| 0.267758823 | -0.101681745 | 0.919009292 | 0.992425616 |
| 1.212079843 | -0.10163647 | 0.919045231 | 0.992425616 |
| 1.118899821 | 0.101635963 | 0.919045633 | 0.992425616 |
| 2.154802784 | -0.101587339 | 0.91908423 | 0.992425616 |
| 0.761570506 | 0.101586903 | 0.919084576 | 0.992425616 |
| 0.150747094 | -0.101540033 | 0.91912178 | 0.992425616 |
| 2.539643976 | 0.101421012 | 0.919216257 | 0.992425616 |
| 1.579083464 | 0.101402725 | 0.919230773 | 0.992425616 |
| 0.28632311 | -0.101373726 | 0.919253793 | 0.992425616 |
| 0.462502803 | 0.101351249 | 0.919271635 | 0.992425616 |
| 0.151022621 | 0.101346556 | 0.91927536 | 0.992425616 |
| 0.556874161 | 0.101346268 | 0.919275589 | 0.992425616 |
| 1.212766827 | -0.10133409 | 0.919285255 | 0.992425616 |
| 2.711639697 | -0.101313581 | 0.919301535 | 0.992425616 |
| 1.064347649 | 0.101305482 | 0.919307964 | 0.992425616 |
| 0.842438999 | 0.1013001 | 0.919312237 | 0.992425616 |

| | | | |
|---|---|---|---|
| 0.62882622 | -0.101257477 | 0.919346071 | 0.992425616 |
| 0.189303826 | -0.101239392 | 0.919360427 | 0.992425616 |
| 0.380522236 | 0.101225689 | 0.919371304 | 0.992425616 |
| 0.429184885 | -0.101175728 | 0.919410964 | 0.992425616 |
| 0.246513158 | 0.101113109 | 0.919460672 | 0.992425616 |
| 0.156686266 | -0.101101403 | 0.919469964 | 0.992425616 |
| 0.596917125 | -0.101062566 | 0.919500794 | 0.992425616 |
| 0.596917125 | -0.101062566 | 0.919500794 | 0.992425616 |
| 0.596917125 | -0.101062566 | 0.919500794 | 0.992425616 |
| 0.596917125 | -0.101062566 | 0.919500794 | 0.992425616 |
| 3.235337035 | -0.101047253 | 0.91951295 | 0.992425616 |
| 0.145750781 | -0.101043911 | 0.919515603 | 0.992425616 |
| 0.21060121 | 0.100950529 | 0.919589731 | 0.992477534 |
| 0.221522027 | 0.100921813 | 0.919612527 | 0.992477534 |
| 0.414044578 | -0.100841258 | 0.919676475 | 0.992520203 |
| 0.278593396 | -0.100762234 | 0.919739207 | 0.992561558 |
| 0.552681321 | 0.100718159 | 0.919774196 | 0.992572971 |
| 0.475977186 | -0.100664818 | 0.919816541 | 0.992574606 |
| 2.705290247 | -0.100620623 | 0.919851625 | 0.992574606 |
| 0.429417113 | 0.100590955 | 0.919875177 | 0.992574606 |
| 3.237131092 | 0.10054125 | 0.919914636 | 0.992574606 |
| 3.234385609 | 0.100529948 | 0.919923608 | 0.992574606 |
| 0.209155146 | 0.100388962 | 0.920035533 | 0.992574606 |
| 0.117172986 | -0.100372206 | 0.920048835 | 0.992574606 |
| 3.233020799 | 0.100369787 | 0.920050755 | 0.992574606 |
| 0.281304652 | 0.100358681 | 0.920059572 | 0.992574606 |
| 0.3694554 | 0.100346925 | 0.920068904 | 0.992574606 |
| 0.419689041 | 0.100231658 | 0.920160413 | 0.992574606 |
| 1.648397284 | -0.100205093 | 0.920181503 | 0.992574606 |
| 2.079757196 | -0.100159789 | 0.920217469 | 0.992574606 |
| 0.167099087 | 0.100114804 | 0.920253183 | 0.992574606 |
| 1.751595402 | -0.10006919 | 0.920289395 | 0.992574606 |
| 0.295310877 | -0.100059075 | 0.920297426 | 0.992574606 |
| 0.562480339 | 0.100015783 | 0.920331795 | 0.992574606 |
| 0.162036822 | 0.100006829 | 0.920338904 | 0.992574606 |
| 2.704451227 | -0.099993598 | 0.920349408 | 0.992574606 |
| 0.250418151 | 0.099991816 | 0.920350823 | 0.992574606 |
| 2.715074219 | 0.099988802 | 0.920353216 | 0.992574606 |
| 0.137382045 | -0.099987783 | 0.920354025 | 0.992574606 |
| 0.347872792 | 0.099954221 | 0.92038067 | 0.992574606 |
| 0.156287105 | 0.099950535 | 0.920383596 | 0.992574606 |
| 0.311198556 | 0.099920418 | 0.920407507 | 0.992574606 |
| 2.737742238 | 0.09985259 | 0.920461356 | 0.992574606 |
| 0.934009084 | -0.099833065 | 0.920476857 | 0.992574606 |
| 2.711096218 | -0.099731405 | 0.920557567 | 0.992574606 |

| | | | |
|---|---|---|---|
| 0.742260783 | 0.099705399 | 0.920578214 | 0.992574606 |
| 2.09071797 | 0.0996612 | 0.920613305 | 0.992574606 |
| 0.686952635 | -0.099623729 | 0.920643054 | 0.992574606 |
| 0.444855239 | -0.099594622 | 0.920666164 | 0.992574606 |
| 1.613527034 | 0.099594607 | 0.920666175 | 0.992574606 |
| 3.227772401 | 0.099569404 | 0.920686185 | 0.992574606 |
| 3.233307226 | -0.099562 | 0.920692064 | 0.992574606 |
| 0.532121278 | -0.099557096 | 0.920695957 | 0.992574606 |
| 0.207045772 | 0.099552347 | 0.920699727 | 0.992574606 |
| 0.859498013 | 0.099547726 | 0.920703396 | 0.992574606 |
| 0.263630571 | 0.099485801 | 0.920752561 | 0.99260129 |
| 0.426551958 | -0.099404211 | 0.92081734 | 0.992644803 |
| 0.119372812 | 0.099365718 | 0.920847901 | 0.992651429 |
| 2.320925471 | -0.099328209 | 0.920877681 | 0.992653581 |
| 2.048679785 | 0.099301703 | 0.920898726 | 0.992653581 |
| 0.645273271 | -0.099183039 | 0.920992942 | 0.992728818 |
| 0.574044878 | 0.099093076 | 0.92106437 | 0.992743109 |
| 1.984288451 | 0.098976671 | 0.921156793 | 0.992743109 |
| 1.6207541 | -0.098905677 | 0.921213162 | 0.992743109 |
| 2.718546158 | 0.098873543 | 0.921238675 | 0.992743109 |
| 0.389199275 | 0.098848124 | 0.921258858 | 0.992743109 |
| 2.223509456 | 0.098846428 | 0.921260205 | 0.992743109 |
| 0.458719106 | -0.098761205 | 0.921327872 | 0.992743109 |
| 1.650265681 | -0.098742533 | 0.921342697 | 0.992743109 |
| 2.633777034 | 0.09873096 | 0.921351886 | 0.992743109 |
| 0.166434798 | -0.098713042 | 0.921366113 | 0.992743109 |
| 0.174075871 | 0.098709083 | 0.921369257 | 0.992743109 |
| 3.22751225 | 0.098686181 | 0.921387441 | 0.992743109 |
| 1.58302884 | 0.098683025 | 0.921389947 | 0.992743109 |
| 0.230096144 | 0.098647883 | 0.92141785 | 0.992743109 |
| 1.083479217 | -0.098625973 | 0.921435247 | 0.992743109 |
| 0.670135412 | 0.098546979 | 0.921497969 | 0.992743109 |
| 0.236770725 | -0.098543916 | 0.921500402 | 0.992743109 |
| 0.388917937 | -0.098519692 | 0.921519636 | 0.992743109 |
| 2.724690593 | -0.098446395 | 0.921577836 | 0.992743109 |
| 1.445484783 | -0.098415512 | 0.921602357 | 0.992743109 |
| 1.61800999 | -0.09840015 | 0.921614556 | 0.992743109 |
| 2.14697007 | -0.098353525 | 0.921651577 | 0.992743109 |
| 0.522359679 | -0.098293461 | 0.92169927 | 0.992743109 |
| 1.157747581 | 0.098293182 | 0.921699492 | 0.992743109 |
| 0.973820711 | -0.098277464 | 0.921711973 | 0.992743109 |
| 0.237825245 | -0.098263627 | 0.92172296 | 0.992743109 |
| 0.135493451 | 0.098262267 | 0.92172404 | 0.992743109 |
| 1.763360128 | 0.09822323 | 0.921755037 | 0.992743109 |
| 0.515492766 | 0.098221231 | 0.921756624 | 0.992743109 |

| | | | |
|---|---|---|---|
| 0.5841555 | 0.098200831 | 0.921772822 | 0.992743109 |
| 0.622346112 | 0.098196434 | 0.921776314 | 0.992743109 |
| 3.230650483 | 0.098178425 | 0.921790614 | 0.992743109 |
| 0.555833693 | 0.098113929 | 0.921841827 | 0.992743109 |
| 0.328262839 | -0.098084278 | 0.921865372 | 0.992743109 |
| 2.122692268 | -0.098050404 | 0.921892269 | 0.992743109 |
| 2.735069928 | 0.098022183 | 0.921914679 | 0.992743109 |
| 0.641515027 | -0.097925614 | 0.921991361 | 0.992743109 |
| 0.289406251 | -0.097912137 | 0.922002063 | 0.992743109 |
| 0.733037403 | 0.097899298 | 0.922012257 | 0.992743109 |
| 0.386446672 | 0.097894282 | 0.92201624 | 0.992743109 |
| 1.649873225 | 0.097853395 | 0.922048708 | 0.992743109 |
| 1.54017128 | 0.097844234 | 0.922055982 | 0.992743109 |
| 0.63361112 | -0.097818943 | 0.922076065 | 0.992743109 |
| 2.764940278 | 0.097813302 | 0.922080544 | 0.992743109 |
| 0.375669261 | -0.09775064 | 0.922130303 | 0.992746353 |
| 0.269166633 | -0.09766252 | 0.922200278 | 0.992746353 |
| 0.930790887 | 0.097625525 | 0.922229655 | 0.992746353 |
| 0.091295582 | -0.097613485 | 0.922239216 | 0.992746353 |
| 0.07530183 | 0.097600158 | 0.922249799 | 0.992746353 |
| 1.115608645 | 0.097567947 | 0.922275378 | 0.992746353 |
| 2.692923388 | -0.097567324 | 0.922275872 | 0.992746353 |
| 0.80494621 | 0.09756352 | 0.922278893 | 0.992746353 |
| 0.373628869 | -0.097509743 | 0.922321597 | 0.992766036 |
| 0.340476189 | -0.097443826 | 0.922373942 | 0.992770036 |
| 1.18210488 | 0.097443567 | 0.922374148 | 0.992770036 |
| 1.685113986 | -0.097290191 | 0.922495946 | 0.992874845 |
| 0.065087682 | 0.09721106 | 0.922558785 | 0.992916195 |
| 1.635666546 | 0.097056463 | 0.922681555 | 0.993000947 |
| 0.698831619 | 0.097050389 | 0.922686379 | 0.993000947 |
| 0.168518356 | -0.096997056 | 0.922728733 | 0.993020244 |
| 1.092446839 | 0.096962253 | 0.922756371 | 0.993023703 |
| 1.352907195 | 0.096919446 | 0.922790366 | 0.993034003 |
| 0.585468934 | -0.09682861 | 0.922862503 | 0.993071561 |
| 0.165999237 | -0.096813985 | 0.922874117 | 0.993071561 |
| 3.231281986 | 0.096752705 | 0.922922783 | 0.993097645 |
| 0.292262435 | 0.096693541 | 0.92296977 | 0.993117282 |
| 2.773694731 | 0.096618081 | 0.923029697 | 0.993117282 |
| 0.593214287 | 0.096504547 | 0.923119863 | 0.993117282 |
| 2.098828903 | -0.096498778 | 0.923124445 | 0.993117282 |
| 0.398370011 | -0.096476192 | 0.923142382 | 0.993117282 |
| 0.871823535 | 0.096458366 | 0.923156539 | 0.993117282 |
| 0.330000746 | 0.096432801 | 0.923176842 | 0.993117282 |
| 2.101035179 | 0.096429489 | 0.923179473 | 0.993117282 |
| 0.62754074 | -0.096422425 | 0.923185083 | 0.993117282 |

| | | | |
|---|---|---|---|
| 0.223967427 | -0.096394914 | 0.923206931 | 0.993117282 |
| 2.136177499 | 0.096391403 | 0.92320972 | 0.993117282 |
| 0.178828489 | -0.096348944 | 0.92324344 | 0.993127279 |
| 0.161099844 | -0.096289309 | 0.923290802 | 0.993145493 |
| 0.66844364 | -0.096230188 | 0.923337755 | 0.993145493 |
| 0.30714367 | -0.096147202 | 0.923403663 | 0.993145493 |
| 0.179369096 | -0.096145768 | 0.923404802 | 0.993145493 |
| 2.111587154 | 0.096120067 | 0.923425214 | 0.993145493 |
| 0.569298365 | -0.096106519 | 0.923435974 | 0.993145493 |
| 0.229797731 | -0.096066786 | 0.92346753 | 0.993145493 |
| 2.692105481 | 0.096066655 | 0.923467635 | 0.993145493 |
| 0.230667525 | 0.096049998 | 0.923480864 | 0.993145493 |
| 1.549283957 | -0.096019772 | 0.923504869 | 0.993145493 |
| 2.101161994 | 0.095976426 | 0.923539296 | 0.993145493 |
| 0.453088916 | 0.095958549 | 0.923553493 | 0.993145493 |
| 0.493524318 | -0.095921436 | 0.923582969 | 0.993150922 |
| 0.36221956 | -0.09585175 | 0.923638316 | 0.99318417 |
| 1.117652662 | 0.095815829 | 0.923666846 | 0.993188581 |
| 2.109532726 | -0.095688929 | 0.923767634 | 0.993270686 |
| 0.119583284 | -0.095617628 | 0.923824264 | 0.993305308 |
| 0.150867861 | 0.095581025 | 0.923853336 | 0.993310298 |
| 0.093772476 | 0.095476313 | 0.923936503 | 0.993351708 |
| 2.699318527 | -0.095466348 | 0.923944418 | 0.993351708 |
| 2.724671639 | -0.095440252 | 0.923965146 | 0.993351708 |
| 3.233132574 | -0.095368989 | 0.924021747 | 0.993372282 |
| 0.630718595 | -0.095331086 | 0.924051852 | 0.993372282 |
| 0.2749681 | -0.095312332 | 0.924066748 | 0.993372282 |
| 0.28733994 | -0.095278589 | 0.924093549 | 0.993372282 |
| 0.346687459 | -0.095235595 | 0.924127698 | 0.993372282 |
| 1.270801743 | -0.095231593 | 0.924130877 | 0.993372282 |
| 0.508065221 | -0.095094141 | 0.924240052 | 0.993377425 |
| 2.100127691 | 0.095072737 | 0.924257052 | 0.993377425 |
| 0.111605253 | 0.095003243 | 0.924312251 | 0.993377425 |
| 0.218924709 | 0.094980945 | 0.924329962 | 0.993377425 |
| 0.402330898 | -0.094960678 | 0.92434606 | 0.993377425 |
| 0.717614889 | -0.094930779 | 0.924369809 | 0.993377425 |
| 2.749911591 | -0.09491254 | 0.924384296 | 0.993377425 |
| 0.836745297 | 0.09489942 | 0.924394717 | 0.993377425 |
| 2.648178983 | 0.094862859 | 0.924423757 | 0.993377425 |
| 0.241376663 | 0.094855478 | 0.92442962 | 0.993377425 |
| 3.233360189 | -0.094847306 | 0.924436111 | 0.993377425 |
| 1.185567995 | -0.094845106 | 0.924437859 | 0.993377425 |
| 1.067421665 | 0.094815626 | 0.924461275 | 0.993377425 |
| 3.231392617 | -0.094756884 | 0.924507934 | 0.993377425 |
| 0.463751184 | -0.094752773 | 0.9245112 | 0.993377425 |

| | | | |
|---|---|---|---|
| 0.302014068 | 0.094604887 | 0.924628668 | 0.993377425 |
| 1.639024412 | 0.09458453 | 0.924644838 | 0.993377425 |
| 0.368142384 | 0.094565408 | 0.924660027 | 0.993377425 |
| 0.349165331 | 0.094555759 | 0.924667691 | 0.993377425 |
| 0.20917981 | 0.09454579 | 0.92467561 | 0.993377425 |
| 0.246195999 | 0.094531133 | 0.924687253 | 0.993377425 |
| 2.843568976 | -0.094491121 | 0.924719035 | 0.993377425 |
| 2.167362991 | 0.094478631 | 0.924728957 | 0.993377425 |
| 3.230400382 | -0.094456578 | 0.924746474 | 0.993377425 |
| 3.230400382 | -0.094456578 | 0.924746474 | 0.993377425 |
| 1.761304621 | -0.094389063 | 0.924800103 | 0.99337857 |
| 0.5669274 | -0.094344797 | 0.924835266 | 0.99337857 |
| 0.236432141 | 0.094204815 | 0.92494646 | 0.99337857 |
| 1.087265603 | -0.094200027 | 0.924950263 | 0.99337857 |
| 0.552217703 | 0.09417203 | 0.924972503 | 0.99337857 |
| 0.564740921 | 0.09416938 | 0.924974608 | 0.99337857 |
| 0.619269217 | 0.094165756 | 0.924977487 | 0.99337857 |
| 3.23628778 | 0.094142687 | 0.924995812 | 0.99337857 |
| 0.36581755 | 0.094131678 | 0.925004557 | 0.99337857 |
| 0.377122129 | -0.094070528 | 0.925053132 | 0.99337857 |
| 3.231042221 | 0.094051778 | 0.925068026 | 0.99337857 |
| 0.216475531 | -0.094048455 | 0.925070666 | 0.99337857 |
| 0.2393478 | -0.094024154 | 0.92508997 | 0.99337857 |
| 0.118202076 | 0.094007399 | 0.925103279 | 0.99337857 |
| 0.257426627 | -0.093993867 | 0.925114029 | 0.99337857 |
| 3.228720986 | 0.093906095 | 0.925183752 | 0.993427201 |
| 0.259404229 | 0.093796711 | 0.925270645 | 0.993449188 |
| 2.851810211 | -0.093791463 | 0.925274814 | 0.993449188 |
| 2.133100599 | -0.09369744 | 0.925349504 | 0.993449188 |
| 1.348153999 | 0.093675586 | 0.925366865 | 0.993449188 |
| 1.348153999 | 0.093675586 | 0.925366865 | 0.993449188 |
| 1.348153999 | 0.093675586 | 0.925366865 | 0.993449188 |
| 3.227245851 | 0.093665007 | 0.925375268 | 0.993449188 |
| 0.19519666 | -0.093617109 | 0.925413318 | 0.99345879 |
| 1.684617767 | 0.093592231 | 0.925433082 | 0.99345879 |
| 0.407087933 | 0.09354488 | 0.925470697 | 0.99347294 |
| 0.289742974 | -0.09345911 | 0.925538833 | 0.993480578 |
| 0.495336616 | 0.093443211 | 0.925551463 | 0.993480578 |
| 0.182359214 | -0.093409163 | 0.925578511 | 0.993480578 |
| 0.312676358 | -0.09339594 | 0.925589016 | 0.993480578 |
| 2.641191966 | -0.093350364 | 0.925625222 | 0.993480578 |
| 1.104378796 | 0.093298472 | 0.925666446 | 0.993480578 |
| 1.689233087 | -0.093292156 | 0.925671464 | 0.993480578 |
| 0.236056288 | 0.093289853 | 0.925673293 | 0.993480578 |
| 2.138838505 | -0.093258672 | 0.925698064 | 0.993480938 |

| | | | |
|---|---|---|---|
| 0.081837957 | -0.093184094 | 0.92575731 | 0.993518298 |
| 0.203067114 | -0.09304074 | 0.925871196 | 0.993529823 |
| 0.334543246 | -0.093030105 | 0.925879644 | 0.993529823 |
| 0.179229168 | -0.092987459 | 0.925913524 | 0.993529823 |
| 3.229345663 | -0.092937158 | 0.925953486 | 0.993529823 |
| 0.313127488 | -0.092920562 | 0.92596667 | 0.993529823 |
| 0.36112291 | 0.092798505 | 0.926063639 | 0.993529823 |
| 0.424046055 | -0.092793713 | 0.926067446 | 0.993529823 |
| 0.372269782 | -0.092756296 | 0.926097172 | 0.993529823 |
| 1.258257866 | 0.092753937 | 0.926099046 | 0.993529823 |
| 1.647013665 | 0.092713887 | 0.926130864 | 0.993529823 |
| 0.43605302 | 0.092710564 | 0.926133504 | 0.993529823 |
| 1.033121566 | 0.092690017 | 0.926149828 | 0.993529823 |
| 0.198973114 | 0.092673566 | 0.926162898 | 0.993529823 |
| 0.290676158 | 0.092621362 | 0.926204372 | 0.993529823 |
| 0.678859515 | -0.092595243 | 0.926225123 | 0.993529823 |
| 0.323358139 | 0.092418928 | 0.926365202 | 0.993529823 |
| 0.267041088 | -0.092401775 | 0.926378829 | 0.993529823 |
| 0.14651725 | 0.092297842 | 0.926461403 | 0.993529823 |
| 0.35236541 | 0.092296385 | 0.92646256 | 0.993529823 |
| 1.63579173 | 0.092285713 | 0.926471039 | 0.993529823 |
| 0.217490501 | 0.092284714 | 0.926471833 | 0.993529823 |
| 1.095141832 | 0.092284064 | 0.926472349 | 0.993529823 |
| 0.124625347 | 0.092255475 | 0.926495063 | 0.993529823 |
| 1.195468054 | 0.092251051 | 0.926498578 | 0.993529823 |
| 1.02841123 | -0.09225036 | 0.926499127 | 0.993529823 |
| 0.10155907 | -0.092232071 | 0.926513658 | 0.993529823 |
| 0.127180521 | -0.092212427 | 0.926529265 | 0.993529823 |
| 0.088361542 | 0.092209976 | 0.926531212 | 0.993529823 |
| 1.583918076 | 0.09219531 | 0.926542864 | 0.993529823 |
| 1.141563575 | -0.092193308 | 0.926544455 | 0.993529823 |
| 1.594402139 | -0.092185395 | 0.926550741 | 0.993529823 |
| 2.1490474 | -0.092161685 | 0.926569579 | 0.993529823 |
| 3.238423358 | 0.09215556 | 0.926574446 | 0.993529823 |
| 1.102504202 | 0.092114766 | 0.926606857 | 0.993538373 |
| 0.272450692 | 0.092015672 | 0.926685588 | 0.993571465 |
| 0.327992253 | -0.092014406 | 0.926686594 | 0.993571465 |
| 3.236764736 | 0.091866114 | 0.926804415 | 0.993619143 |
| 2.697246454 | 0.091858408 | 0.926810538 | 0.993619143 |
| 3.229422946 | -0.091832726 | 0.926830942 | 0.993619143 |
| 0.1694495 | -0.091823799 | 0.926838035 | 0.993619143 |
| 0.247015147 | 0.091791548 | 0.926863659 | 0.993619143 |
| 0.835919614 | 0.091773885 | 0.926877693 | 0.993619143 |
| 0.157697929 | -0.09165882 | 0.926969116 | 0.99369095 |
| 1.236790029 | 0.091535059 | 0.92706745 | 0.993728728 |

| | | | |
|---|---|---|---|
| 0.264634531 | 0.091506675 | 0.927090002 | 0.993728728 |
| 1.152866214 | -0.091490408 | 0.927102927 | 0.993728728 |
| 1.687418242 | 0.091473416 | 0.927116429 | 0.993728728 |
| 0.266152943 | 0.09146066 | 0.927126564 | 0.993728728 |
| 2.736048759 | 0.091346016 | 0.927217655 | 0.993794651 |
| 0.113541498 | -0.091321727 | 0.927236954 | 0.993794651 |
| 0.358675177 | -0.091288733 | 0.927263171 | 0.993796552 |
| 2.161496724 | 0.091254006 | 0.927290763 | 0.993799928 |
| 0.682236981 | 0.091137171 | 0.927383597 | 0.993858432 |
| 0.080535486 | 0.091123776 | 0.927394241 | 0.993858432 |
| 3.232861181 | -0.091066574 | 0.927439693 | 0.993880944 |
| 0.367280587 | 0.091030043 | 0.92746872 | 0.993885854 |
| 0.629489387 | 0.090896715 | 0.927574661 | 0.993973184 |
| 1.158316603 | -0.090831077 | 0.927626816 | 0.994002875 |
| 1.20429242 | -0.090777941 | 0.927669038 | 0.994021921 |
| 0.656939311 | -0.090669819 | 0.927754953 | 0.994046768 |
| 2.735341586 | 0.090666841 | 0.927757319 | 0.994046768 |
| 1.171013241 | -0.090656452 | 0.927765574 | 0.994046768 |
| 2.140312429 | -0.090586164 | 0.927821426 | 0.994060103 |
| 1.626855223 | -0.090579253 | 0.927826918 | 0.994060103 |
| 0.114786117 | -0.090450209 | 0.927929459 | 0.994121259 |
| 0.096871958 | -0.090445878 | 0.927932901 | 0.994121259 |
| 1.156149797 | -0.090334689 | 0.928021255 | 0.99414203 |
| 0.225730943 | 0.090328643 | 0.928026059 | 0.99414203 |
| 1.619241521 | 0.090315487 | 0.928036514 | 0.99414203 |
| 2.752900505 | 0.090280321 | 0.928064458 | 0.99414203 |
| 1.698197805 | -0.090267626 | 0.928074546 | 0.99414203 |
| 0.092718786 | -0.090145971 | 0.928171219 | 0.994206242 |
| 0.569901606 | -0.090130646 | 0.928183396 | 0.994206242 |
| 0.229062225 | -0.090048632 | 0.928248569 | 0.994242226 |
| 2.120735537 | 0.090026825 | 0.928265898 | 0.994242226 |
| 1.116889643 | -0.089916392 | 0.928353655 | 0.994255016 |
| 1.104926028 | 0.089902855 | 0.928364412 | 0.994255016 |
| 2.671020432 | 0.089892407 | 0.928372715 | 0.994255016 |
| 0.305595425 | 0.089763949 | 0.928474797 | 0.994255016 |
| 0.317968742 | -0.089733559 | 0.928498947 | 0.994255016 |
| 0.427832683 | -0.08973173 | 0.928500401 | 0.994255016 |
| 0.825609635 | -0.089694323 | 0.928530127 | 0.994255016 |
| 0.988308527 | 0.08966862 | 0.928550553 | 0.994255016 |
| 0.201889502 | -0.089630352 | 0.928580964 | 0.994255016 |
| 3.229265004 | 0.089620613 | 0.928588704 | 0.994255016 |
| 0.365595498 | -0.089583785 | 0.92861797 | 0.994255016 |
| 2.69431531 | -0.089569597 | 0.928629245 | 0.994255016 |
| 0.347482193 | 0.089551663 | 0.928643497 | 0.994255016 |
| 0.553479499 | 0.089539936 | 0.928652817 | 0.994255016 |

| | | | |
|---|---|---|---|
| 0.541496453 | 0.089523673 | 0.928665741 | 0.994255016 |
| 2.1077781 | -0.089519439 | 0.928669106 | 0.994255016 |
| 0.204829622 | 0.089473089 | 0.92870594 | 0.99426273 |
| 0.470523739 | -0.089417001 | 0.928750512 | 0.99426273 |
| 3.227452304 | -0.089391452 | 0.928770816 | 0.99426273 |
| 1.389464692 | -0.089387286 | 0.928774128 | 0.99426273 |
| 2.721520698 | 0.089277034 | 0.928861746 | 0.994330346 |
| 1.026644154 | 0.089150999 | 0.928961907 | 0.994411385 |
| 0.352945256 | 0.08909275 | 0.929008199 | 0.994434756 |
| 0.58124234 | 0.088950825 | 0.929120991 | 0.994510915 |
| 2.702212502 | -0.088920731 | 0.929144908 | 0.994510915 |
| 2.715870185 | 0.088887325 | 0.929171457 | 0.994510915 |
| 0.246534674 | -0.088880113 | 0.929177189 | 0.994510915 |
| 0.179408793 | 0.08860024 | 0.929399618 | 0.994648026 |
| 0.084159943 | 0.0885744 | 0.929420154 | 0.994648026 |
| 2.159252577 | -0.088540379 | 0.929447192 | 0.994648026 |
| 3.233714305 | 0.088534065 | 0.92945221 | 0.994648026 |
| 2.135491142 | 0.088525719 | 0.929458843 | 0.994648026 |
| 2.746816636 | -0.088496509 | 0.929482058 | 0.994648026 |
| 2.075587487 | -0.088486047 | 0.929490373 | 0.994648026 |
| 0.37428922 | 0.088472674 | 0.929501002 | 0.994648026 |
| 0.128122844 | 0.088435269 | 0.929530731 | 0.99465366 |
| 0.189951226 | -0.088331088 | 0.92961353 | 0.994716081 |
| 1.626331075 | 0.088286448 | 0.92964901 | 0.994727866 |
| 0.467647785 | -0.088196277 | 0.929720677 | 0.994740153 |
| 0.767404435 | 0.088171254 | 0.929740564 | 0.994740153 |
| 0.079491117 | -0.088089851 | 0.929805263 | 0.994740153 |
| 1.144377955 | 0.088077321 | 0.929815222 | 0.994740153 |
| 1.591174528 | -0.088037463 | 0.9298469 | 0.994740153 |
| 1.107200708 | 0.088030557 | 0.929852389 | 0.994740153 |
| 2.051650023 | -0.087913362 | 0.929945536 | 0.994740153 |
| 0.270984587 | 0.087874885 | 0.929976118 | 0.994740153 |
| 1.155299045 | 0.087864049 | 0.929984731 | 0.994740153 |
| 2.130095017 | -0.087835113 | 0.93000773 | 0.994740153 |
| 2.065058468 | -0.08775721 | 0.930069648 | 0.994740153 |
| 1.116068267 | -0.087732165 | 0.930089554 | 0.994740153 |
| 1.078357876 | 0.08771857 | 0.93010036 | 0.994740153 |
| 0.193584549 | -0.087715998 | 0.930102404 | 0.994740153 |
| 3.236980556 | -0.08762347 | 0.930175948 | 0.994740153 |
| 2.091363999 | -0.087613976 | 0.930183493 | 0.994740153 |
| 0.199057365 | 0.087586706 | 0.930205168 | 0.994740153 |
| 0.442275496 | 0.087577538 | 0.930212456 | 0.994740153 |
| 1.178829724 | 0.087572901 | 0.930216141 | 0.994740153 |
| 2.703783523 | -0.087500882 | 0.930273385 | 0.994740153 |
| 2.724171782 | 0.087485213 | 0.930285838 | 0.994740153 |

| | | | |
|---|---|---|---|
| 1.59399866 | 0.087481599 | 0.930288711 | 0.994740153 |
| 0.133867276 | 0.087436402 | 0.930324636 | 0.994740153 |
| 0.253183905 | -0.087412456 | 0.930343669 | 0.994740153 |
| 0.409739393 | 0.087384217 | 0.930366114 | 0.994740153 |
| 2.712740907 | 0.087337778 | 0.930403026 | 0.994740153 |
| 0.487997166 | -0.08733028 | 0.930408986 | 0.994740153 |
| 1.193683522 | 0.087313282 | 0.930422497 | 0.994740153 |
| 1.377148218 | -0.087288828 | 0.930441934 | 0.994740153 |
| 2.104383616 | -0.087243916 | 0.930477633 | 0.994740153 |
| 2.713191811 | 0.087192376 | 0.930518599 | 0.994740153 |
| 0.534543296 | -0.087153364 | 0.930549608 | 0.994740153 |
| 1.246244164 | 0.087098014 | 0.930593604 | 0.994740153 |
| 0.196119795 | -0.087038938 | 0.930640561 | 0.994740153 |
| 0.683377678 | 0.087016414 | 0.930658465 | 0.994740153 |
| 1.140102942 | -0.087008407 | 0.93066483 | 0.994740153 |
| 0.544208224 | -0.086990561 | 0.930679015 | 0.994740153 |
| 1.653661252 | -0.086973366 | 0.930692683 | 0.994740153 |
| 0.410861119 | 0.086935751 | 0.930722582 | 0.994740153 |
| 0.0991436 | 0.086927711 | 0.930728973 | 0.994740153 |
| 0.235248092 | 0.086926274 | 0.930730115 | 0.994740153 |
| 0.363354466 | 0.086923571 | 0.930732263 | 0.994740153 |
| 0.098013835 | 0.086881372 | 0.930765806 | 0.994740153 |
| 0.461864259 | 0.086857752 | 0.930784581 | 0.994740153 |
| 0.561379868 | -0.086771386 | 0.930853232 | 0.994740153 |
| 1.192654999 | 0.086762019 | 0.930860678 | 0.994740153 |
| 0.146437855 | -0.086750097 | 0.930870155 | 0.994740153 |
| 3.229616805 | -0.086653313 | 0.930947087 | 0.994740153 |
| 0.404542724 | -0.0865953 | 0.930993202 | 0.994740153 |
| 2.769958075 | 0.086559237 | 0.931021868 | 0.994740153 |
| 0.238298765 | 0.086550704 | 0.931028652 | 0.994740153 |
| 0.699290194 | -0.086536795 | 0.931039707 | 0.994740153 |
| 1.642401205 | 0.086486541 | 0.931079655 | 0.994740153 |
| 2.119836365 | -0.08648101 | 0.931084051 | 0.994740153 |
| 1.635962461 | 0.086398793 | 0.931149407 | 0.994740153 |
| 0.240499589 | 0.086346588 | 0.931190905 | 0.994740153 |
| 0.208484959 | -0.08632526 | 0.931207859 | 0.994740153 |
| 0.194320921 | -0.086310418 | 0.931219657 | 0.994740153 |
| 2.658777142 | 0.08621355 | 0.93129666 | 0.994740153 |
| 0.077512125 | 0.086162843 | 0.931336968 | 0.994740153 |
| 2.112810354 | 0.086155256 | 0.931342999 | 0.994740153 |
| 0.132108859 | -0.086119104 | 0.931371737 | 0.994740153 |
| 1.165083234 | -0.086089543 | 0.931395236 | 0.994740153 |
| 2.731692724 | -0.086035774 | 0.931437979 | 0.994740153 |
| 0.569731811 | -0.086016329 | 0.931453436 | 0.994740153 |
| 0.564122429 | -0.085984314 | 0.931478886 | 0.994740153 |

| | | | |
|---|---|---|---|
| 2.095681404 | -0.085973567 | 0.93148743 | 0.994740153 |
| 0.2414464 | 0.08593602 | 0.931517277 | 0.994740153 |
| 0.261296522 | 0.085902435 | 0.931543976 | 0.994740153 |
| 2.145849533 | 0.085902329 | 0.93154406 | 0.994740153 |
| 2.11576751 | 0.085861238 | 0.931576726 | 0.994740153 |
| 0.24049717 | 0.085849343 | 0.931586181 | 0.994740153 |
| 0.105890808 | 0.085836349 | 0.93159651 | 0.994740153 |
| 1.286242394 | -0.085828034 | 0.931603121 | 0.994740153 |
| 1.607827837 | 0.085670962 | 0.931727986 | 0.994740153 |
| 0.151178246 | 0.085669478 | 0.931729166 | 0.994740153 |
| 0.474395359 | 0.085633021 | 0.931758148 | 0.994740153 |
| 0.366314583 | 0.085626477 | 0.93176335 | 0.994740153 |
| 3.231563686 | 0.085610784 | 0.931775825 | 0.994740153 |
| 1.302728187 | 0.085541412 | 0.931830974 | 0.994740153 |
| 2.742306878 | -0.085528769 | 0.931841025 | 0.994740153 |
| 2.693611135 | 0.085527859 | 0.931841748 | 0.994740153 |
| 2.742319766 | 0.085522126 | 0.931846306 | 0.994740153 |
| 0.119668562 | -0.085470968 | 0.931886975 | 0.994740153 |
| 0.584293962 | -0.085464584 | 0.93189205 | 0.994740153 |
| 1.555636786 | -0.085408186 | 0.931936885 | 0.994740153 |
| 3.230181163 | 0.085387758 | 0.931953125 | 0.994740153 |
| 2.693029976 | 0.08536016 | 0.931975065 | 0.994740153 |
| 3.227817496 | 0.085321542 | 0.932005766 | 0.994740153 |
| 1.504332176 | 0.085274111 | 0.932043473 | 0.994740153 |
| 3.229640847 | -0.085267595 | 0.932048653 | 0.994740153 |
| 0.187740921 | 0.085244762 | 0.932066805 | 0.994740153 |
| 0.145059402 | -0.085203966 | 0.932099238 | 0.994740153 |
| 0.531803318 | -0.085185869 | 0.932113625 | 0.994740153 |
| 0.283888528 | 0.085185792 | 0.932113686 | 0.994740153 |
| 0.128631918 | 0.085176392 | 0.932121159 | 0.994740153 |
| 0.172837083 | 0.085118671 | 0.932167047 | 0.994740153 |
| 0.544975681 | -0.085110826 | 0.932173283 | 0.994740153 |
| 1.558503256 | 0.085082166 | 0.932196069 | 0.994740153 |
| 0.646881934 | 0.085064383 | 0.932210206 | 0.994740153 |
| 0.121973577 | -0.085029898 | 0.932237621 | 0.994740153 |
| 2.710383312 | -0.085008969 | 0.93225426 | 0.994740153 |
| 2.108171212 | 0.085001579 | 0.932260136 | 0.994740153 |
| 3.23525718 | -0.084923822 | 0.932321953 | 0.994740153 |
| 0.099081315 | -0.084904623 | 0.932337217 | 0.994740153 |
| 1.198336907 | -0.084882257 | 0.932354998 | 0.994740153 |
| 3.231445813 | -0.084879131 | 0.932357483 | 0.994740153 |
| 3.231445813 | -0.084879131 | 0.932357483 | 0.994740153 |
| 0.266149342 | 0.084838357 | 0.932389899 | 0.994740153 |
| 0.648795507 | 0.084818444 | 0.93240573 | 0.994740153 |
| 0.695369267 | 0.084798689 | 0.932421436 | 0.994740153 |

| | | | |
| --- | --- | --- | --- |
| 1.284607349 | -0.084784375 | 0.932432816 | 0.994740153 |
| 0.166989834 | -0.08476392 | 0.932449078 | 0.994740153 |
| 0.883110189 | -0.084757033 | 0.932454554 | 0.994740153 |
| 2.160567043 | 0.084702234 | 0.93249812 | 0.994740153 |
| 0.218182317 | 0.084693173 | 0.932505323 | 0.994740153 |
| 0.098327392 | 0.084667603 | 0.932525652 | 0.994740153 |
| 2.679954682 | -0.084623071 | 0.932561057 | 0.994740153 |
| 1.658721744 | 0.084588947 | 0.932588187 | 0.994740153 |
| 1.163701706 | -0.084529579 | 0.932635386 | 0.994740153 |
| 3.229140078 | 0.084471277 | 0.932681739 | 0.994740153 |
| 0.182145575 | 0.084467297 | 0.932684903 | 0.994740153 |
| 0.345834437 | -0.084448198 | 0.932700088 | 0.994740153 |
| 0.152027212 | 0.084409489 | 0.932730863 | 0.994740153 |
| 0.132068216 | -0.084360006 | 0.932770205 | 0.994740153 |
| 0.543596565 | -0.084328671 | 0.932795117 | 0.994740153 |
| 3.230749301 | 0.084280165 | 0.932833682 | 0.994740153 |
| 1.749620847 | 0.084179979 | 0.932913336 | 0.994740153 |
| 2.11925767 | -0.084135335 | 0.932948831 | 0.994740153 |
| 0.544459159 | -0.084128713 | 0.932954096 | 0.994740153 |
| 0.445855876 | 0.084118182 | 0.932962469 | 0.994740153 |
| 0.520049253 | 0.084062207 | 0.933006972 | 0.994740153 |
| 1.108764813 | -0.084053303 | 0.933014052 | 0.994740153 |
| 0.348429929 | -0.084033275 | 0.933029976 | 0.994740153 |
| 1.52493094 | -0.083992409 | 0.933062467 | 0.994740153 |
| 1.649533209 | 0.083947054 | 0.933098528 | 0.994740153 |
| 3.229838091 | -0.083940698 | 0.933103581 | 0.994740153 |
| 0.60325507 | -0.083861968 | 0.933166178 | 0.994740153 |
| 0.691326293 | 0.08381995 | 0.933199586 | 0.994740153 |
| 0.523768326 | -0.083805366 | 0.933211182 | 0.994740153 |
| 0.449959137 | 0.083795464 | 0.933219055 | 0.994740153 |
| 0.523710104 | 0.083778672 | 0.933232406 | 0.994740153 |
| 1.619105559 | -0.083776804 | 0.933233891 | 0.994740153 |
| 0.451790242 | -0.083776684 | 0.933233986 | 0.994740153 |
| 0.464600665 | -0.08376184 | 0.933245788 | 0.994740153 |
| 0.229626275 | -0.083760614 | 0.933246764 | 0.994740153 |
| 0.474678119 | 0.083747738 | 0.933257001 | 0.994740153 |
| 0.072698001 | -0.083668897 | 0.933319687 | 0.99478089 |
| 0.534633567 | -0.083552786 | 0.933412007 | 0.994783108 |
| 2.638459751 | 0.083531739 | 0.933428742 | 0.994783108 |
| 2.115683045 | 0.083515184 | 0.933441905 | 0.994783108 |
| 1.169704565 | -0.083507606 | 0.93344793 | 0.994783108 |
| 0.147278528 | 0.083498896 | 0.933454856 | 0.994783108 |
| 1.228097971 | -0.0834543 | 0.933490314 | 0.994783108 |
| 0.208828404 | 0.083443245 | 0.933499104 | 0.994783108 |
| 0.335092016 | 0.083393577 | 0.933538596 | 0.994783108 |

| | | | |
|---|---|---|---|
| 0.120433147 | -0.083389331 | 0.933541971 | 0.994783108 |
| 1.514323786 | -0.083332653 | 0.933587037 | 0.994805057 |
| 0.133579022 | -0.083240012 | 0.933660698 | 0.994830268 |
| 0.373695366 | 0.083213526 | 0.933681758 | 0.994830268 |
| 1.588682911 | -0.083185578 | 0.93370398 | 0.994830268 |
| 0.269518521 | -0.083165852 | 0.933719665 | 0.994830268 |
| 0.166871703 | -0.083097118 | 0.933774317 | 0.994830268 |
| 0.419879505 | 0.083080629 | 0.933787428 | 0.994830268 |
| 0.917271999 | 0.082981512 | 0.93386624 | 0.994830268 |
| 3.232651124 | -0.082954731 | 0.933887535 | 0.994830268 |
| 0.346601201 | 0.082884267 | 0.933943564 | 0.994830268 |
| 1.573858688 | 0.082883634 | 0.933944067 | 0.994830268 |
| 0.724410725 | 0.082854207 | 0.933967467 | 0.994830268 |
| 0.348998966 | -0.082840449 | 0.933978406 | 0.994830268 |
| 1.634436814 | 0.082810743 | 0.934002027 | 0.994830268 |
| 0.256823632 | -0.082805339 | 0.934006324 | 0.994830268 |
| 2.124213352 | 0.082795136 | 0.934014437 | 0.994830268 |
| 2.13543574 | 0.082782123 | 0.934024784 | 0.994830268 |
| 0.346597426 | 0.082758699 | 0.93404341 | 0.994830268 |
| 0.132045752 | 0.082748996 | 0.934051126 | 0.994830268 |
| 1.052138071 | 0.082635138 | 0.934141661 | 0.994877012 |
| 1.219692713 | 0.082632256 | 0.934143953 | 0.994877012 |
| 0.086471484 | 0.082566108 | 0.934196551 | 0.99490697 |
| 1.08883862 | 0.082511727 | 0.934239793 | 0.994926961 |
| 2.053853167 | -0.08247733 | 0.934267145 | 0.994930029 |
| 3.232010274 | 0.082333587 | 0.934381447 | 0.995025691 |
| 1.604433633 | 0.082262121 | 0.934438276 | 0.995034219 |
| 0.133218064 | -0.082261961 | 0.934438402 | 0.995034219 |
| 0.113758678 | 0.08222093 | 0.93447103 | 0.995037754 |
| 0.121689882 | -0.082196234 | 0.934490668 | 0.995037754 |
| 2.56772716 | -0.08214065 | 0.934534868 | 0.995058758 |
| 0.368852637 | -0.082105802 | 0.934562579 | 0.995062205 |
| 3.239868607 | -0.081987586 | 0.934656585 | 0.995078634 |
| 0.329004856 | -0.081948076 | 0.934688004 | 0.995078634 |
| 0.216507808 | 0.081914579 | 0.934714641 | 0.995078634 |
| 1.227532083 | -0.081857785 | 0.934759804 | 0.995078634 |
| 1.6493299 | -0.081856494 | 0.934760831 | 0.995078634 |
| 0.617301954 | -0.081842145 | 0.934772242 | 0.995078634 |
| 0.291431266 | 0.081820579 | 0.934789391 | 0.995078634 |
| 2.10458589 | -0.081774695 | 0.93482588 | 0.995078634 |
| 3.232936738 | 0.081677667 | 0.934903038 | 0.995078634 |
| 2.117578155 | 0.081649809 | 0.934925192 | 0.995078634 |
| 2.117578155 | 0.081649809 | 0.934925192 | 0.995078634 |
| 2.117578155 | 0.081649809 | 0.934925192 | 0.995078634 |
| 0.104042352 | -0.081576648 | 0.934983372 | 0.995078634 |

| | | | |
| --- | --- | --- | --- |
| 0.461569334 | 0.081569807 | 0.934988812 | 0.995078634 |
| 0.260526525 | -0.081504855 | 0.935040464 | 0.995078634 |
| 1.010335326 | -0.081428884 | 0.93510088 | 0.995078634 |
| 1.216684859 | 0.081414573 | 0.93511226 | 0.995078634 |
| 2.754523066 | -0.081355145 | 0.93515952 | 0.995078634 |
| 2.776895785 | -0.081326121 | 0.935182602 | 0.995078634 |
| 2.676916466 | 0.081321206 | 0.93518651 | 0.995078634 |
| 0.216580922 | 0.081289426 | 0.935211783 | 0.995078634 |
| 2.658296761 | -0.081257308 | 0.935237325 | 0.995078634 |
| 2.118500773 | 0.081249197 | 0.935243775 | 0.995078634 |
| 0.209918323 | -0.081196534 | 0.935285656 | 0.995078634 |
| 2.123676304 | -0.081063085 | 0.935391783 | 0.995078634 |
| 0.276365918 | 0.080975539 | 0.935461406 | 0.995078634 |
| 0.121525537 | -0.080947516 | 0.935483691 | 0.995078634 |
| 0.655899083 | -0.080937897 | 0.935491341 | 0.995078634 |
| 2.722375498 | 0.080936905 | 0.93549213 | 0.995078634 |
| 1.142281797 | 0.080923546 | 0.935502755 | 0.995078634 |
| 2.856574155 | -0.080892964 | 0.935527076 | 0.995078634 |
| 0.197926583 | 0.080847661 | 0.935563104 | 0.995078634 |
| 1.617562899 | 0.080840429 | 0.935568855 | 0.995078634 |
| 0.472212374 | 0.080770167 | 0.935624734 | 0.995078634 |
| 0.061563035 | 0.080663593 | 0.935709491 | 0.995078634 |
| 0.680841503 | -0.080641535 | 0.935727033 | 0.995078634 |
| 2.130441109 | -0.080565167 | 0.935787769 | 0.995078634 |
| 3.235263834 | -0.080562983 | 0.935789506 | 0.995078634 |
| 0.395302947 | -0.080476479 | 0.935858303 | 0.995078634 |
| 2.108085867 | -0.080465992 | 0.935866643 | 0.995078634 |
| 2.038033295 | -0.080444412 | 0.935883806 | 0.995078634 |
| 0.150058427 | -0.080433124 | 0.935892783 | 0.995078634 |
| 2.108397279 | -0.080285359 | 0.936010302 | 0.995078634 |
| 1.695355737 | -0.080273261 | 0.936019924 | 0.995078634 |
| 3.242208529 | -0.080230891 | 0.936053622 | 0.995078634 |
| 0.544091237 | -0.080197861 | 0.936079892 | 0.995078634 |
| 0.51552017 | 0.080181809 | 0.936092658 | 0.995078634 |
| 0.569198138 | 0.080086753 | 0.936168259 | 0.995078634 |
| 2.716176556 | -0.080068031 | 0.936183149 | 0.995078634 |
| 1.693029132 | 0.080017935 | 0.936222992 | 0.995078634 |
| 3.235794668 | 0.079856352 | 0.936351505 | 0.995078634 |
| 0.199257459 | -0.07984582 | 0.936359882 | 0.995078634 |
| 1.17870356 | -0.079815868 | 0.936383703 | 0.995078634 |
| 0.28024901 | -0.079792883 | 0.936401985 | 0.995078634 |
| 0.3625542 | 0.079780185 | 0.936412084 | 0.995078634 |
| 1.25796786 | 0.079682908 | 0.936489453 | 0.995078634 |
| 0.454519054 | -0.079680395 | 0.936491452 | 0.995078634 |
| 2.696609805 | -0.079673101 | 0.936497254 | 0.995078634 |

| | | | |
|---|---|---|---|
| 3.233860175 | 0.079668469 | 0.936500938 | 0.995078634 |
| 0.623871375 | -0.079650557 | 0.936515184 | 0.995078634 |
| 2.689221851 | 0.079611935 | 0.936545902 | 0.995078634 |
| 0.088699853 | 0.079574209 | 0.936575908 | 0.995078634 |
| 0.577166923 | 0.079529195 | 0.936611711 | 0.995078634 |
| 3.232484946 | -0.079452645 | 0.936672596 | 0.995078634 |
| 1.168879438 | 0.079431837 | 0.936689146 | 0.995078634 |
| 1.184367594 | 0.079389255 | 0.936723015 | 0.995078634 |
| 0.285730529 | -0.0793635 | 0.9367435 | 0.995078634 |
| 0.215294736 | -0.079342023 | 0.936760582 | 0.995078634 |
| 1.064716117 | -0.079339101 | 0.936762906 | 0.995078634 |
| 1.618155317 | -0.079327071 | 0.936772475 | 0.995078634 |
| 1.098412148 | 0.079306476 | 0.936788855 | 0.995078634 |
| 0.228705836 | -0.079305622 | 0.936789535 | 0.995078634 |
| 1.609518282 | 0.079305048 | 0.936789991 | 0.995078634 |
| 0.470205087 | -0.079239279 | 0.936842302 | 0.995078634 |
| 1.439568882 | -0.079189056 | 0.936882249 | 0.995078634 |
| 3.229739435 | -0.07918121 | 0.93688849 | 0.995078634 |
| 2.671726918 | 0.07916307 | 0.936902918 | 0.995078634 |
| 0.409891451 | 0.079141445 | 0.936920118 | 0.995078634 |
| 2.674292153 | -0.079137412 | 0.936923326 | 0.995078634 |
| 2.18208813 | 0.07907431 | 0.936973517 | 0.995078634 |
| 0.307232985 | -0.079056945 | 0.936987329 | 0.995078634 |
| 2.745435317 | 0.079021843 | 0.937015249 | 0.995078634 |
| 0.495714956 | 0.079000584 | 0.937032159 | 0.995078634 |
| 0.33359155 | -0.078999632 | 0.937032916 | 0.995078634 |
| 0.357502947 | -0.07889249 | 0.937118137 | 0.995078634 |
| 0.400398538 | 0.078888012 | 0.937121698 | 0.995078634 |
| 0.59159276 | -0.078868423 | 0.93713728 | 0.995078634 |
| 3.233488309 | -0.078864303 | 0.937140557 | 0.995078634 |
| 0.430033438 | 0.078843036 | 0.937157473 | 0.995078634 |
| 0.40787785 | 0.07882889 | 0.937168725 | 0.995078634 |
| 0.756759407 | 0.078823337 | 0.937173142 | 0.995078634 |
| 1.684075202 | -0.078788956 | 0.937200488 | 0.995078634 |
| 2.113497851 | 0.078763277 | 0.937220914 | 0.995078634 |
| 0.263797711 | -0.07876243 | 0.937221588 | 0.995078634 |
| 0.600704925 | -0.07874093 | 0.937238689 | 0.995078634 |
| 2.801945369 | 0.078726442 | 0.937250213 | 0.995078634 |
| 0.390700818 | -0.078682898 | 0.937284849 | 0.995078634 |
| 1.132648503 | -0.078626318 | 0.937329854 | 0.995078634 |
| 0.319861191 | -0.078580662 | 0.93736617 | 0.995078634 |
| 0.439519229 | 0.078573461 | 0.937371897 | 0.995078634 |
| 0.677932468 | -0.078558074 | 0.937384137 | 0.995078634 |
| 1.632781565 | 0.078541504 | 0.937397317 | 0.995078634 |
| 0.544248878 | 0.078525166 | 0.937410312 | 0.995078634 |

| | | | |
|---|---|---|---|
| 1.700676713 | 0.078508859 | 0.937423283 | 0.995078634 |
| 1.194654262 | 0.078505015 | 0.937426341 | 0.995078634 |
| 3.231927378 | -0.078502668 | 0.937428208 | 0.995078634 |
| 0.141157271 | 0.078492883 | 0.937435991 | 0.995078634 |
| 0.148844233 | 0.078434151 | 0.937482709 | 0.995078634 |
| 0.318213071 | -0.078389714 | 0.937518056 | 0.995078634 |
| 2.091152682 | 0.078373369 | 0.937531057 | 0.995078634 |
| 2.892264773 | -0.078365108 | 0.937537628 | 0.995078634 |
| 2.677356048 | -0.0783649 | 0.937537794 | 0.995078634 |
| 0.435094957 | 0.078320047 | 0.937573471 | 0.995078634 |
| 1.359304837 | -0.078316926 | 0.937575953 | 0.995078634 |
| 0.167824518 | -0.078313112 | 0.937578987 | 0.995078634 |
| 1.69009922 | 0.078275958 | 0.937608541 | 0.995078634 |
| 3.22935383 | 0.07825825 | 0.937622627 | 0.995078634 |
| 1.228550393 | -0.078257332 | 0.937623358 | 0.995078634 |
| 0.611220035 | -0.07819817 | 0.937670418 | 0.995078634 |
| 0.114393174 | 0.078194656 | 0.937673213 | 0.995078634 |
| 0.196104943 | 0.078179113 | 0.937685577 | 0.995078634 |
| 1.187576388 | 0.078157699 | 0.937702611 | 0.995078634 |
| 0.290582108 | 0.078149357 | 0.937709246 | 0.995078634 |
| 1.072534114 | -0.078141865 | 0.937715206 | 0.995078634 |
| 1.072534114 | -0.078141865 | 0.937715206 | 0.995078634 |
| 3.230427369 | 0.078106134 | 0.937743628 | 0.995078634 |
| 0.318486472 | -0.078085436 | 0.937760092 | 0.995078634 |
| 0.598446886 | -0.078055082 | 0.937784237 | 0.995078634 |
| 0.492707917 | -0.07801309 | 0.93781764 | 0.995078634 |
| 0.249057316 | 0.077939751 | 0.937875979 | 0.995078634 |
| 0.968151794 | -0.077937793 | 0.937877536 | 0.995078634 |
| 0.415585809 | -0.07789182 | 0.937914107 | 0.995078634 |
| 2.740620425 | 0.077879555 | 0.937923863 | 0.995078634 |
| 0.276845501 | -0.077836943 | 0.937957759 | 0.995078634 |
| 0.674900866 | -0.077820077 | 0.937971176 | 0.995078634 |
| 0.835474715 | -0.077785171 | 0.937998943 | 0.995078634 |
| 2.136697042 | 0.077723527 | 0.938047979 | 0.995078634 |
| 0.337397788 | 0.077708251 | 0.938060131 | 0.995078634 |
| 3.238022342 | -0.077692545 | 0.938072624 | 0.995078634 |
| 0.209264462 | -0.077659699 | 0.938098753 | 0.995078634 |
| 0.384121689 | -0.077626039 | 0.938125529 | 0.995078634 |
| 0.414043498 | 0.077563383 | 0.938175371 | 0.995078634 |
| 3.235486403 | 0.077556035 | 0.938181216 | 0.995078634 |
| 1.666899226 | -0.077553445 | 0.938183276 | 0.995078634 |
| 0.155411891 | 0.07754843 | 0.938187266 | 0.995078634 |
| 0.782608037 | -0.07753388 | 0.93819884 | 0.995078634 |
| 0.201634226 | -0.077518272 | 0.938211256 | 0.995078634 |
| 1.63233241 | 0.077498115 | 0.938227291 | 0.995078634 |

| | | | |
|---|---|---|---|
| 0.169904447 | 0.07744012 | 0.938273426 | 0.995078634 |
| 2.704229108 | -0.077416612 | 0.938292126 | 0.995078634 |
| 0.201393635 | 0.077389303 | 0.93831385 | 0.995078634 |
| 0.754484361 | 0.077283039 | 0.938398384 | 0.995078634 |
| 0.091222047 | -0.077224488 | 0.938444962 | 0.995078634 |
| 1.671972846 | -0.07717332 | 0.938485666 | 0.995078634 |
| 0.760656154 | -0.077133767 | 0.938517131 | 0.995078634 |
| 0.486944301 | -0.077045716 | 0.938587177 | 0.995078634 |
| 0.605799499 | -0.076990801 | 0.938630863 | 0.995078634 |
| 0.538990479 | 0.076987837 | 0.938633221 | 0.995078634 |
| 2.135855236 | 0.076979003 | 0.938640248 | 0.995078634 |
| 0.201450352 | -0.076958679 | 0.938656417 | 0.995078634 |
| 2.638823011 | 0.07694619 | 0.938666352 | 0.995078634 |
| 0.840075057 | 0.076925094 | 0.938683135 | 0.995078634 |
| 3.234211972 | 0.076875458 | 0.938722621 | 0.995078634 |
| 1.040419356 | 0.076819026 | 0.938767515 | 0.995078634 |
| 1.127468933 | -0.0768086 | 0.938775809 | 0.995078634 |
| 3.23184085 | -0.076775475 | 0.938802161 | 0.995078634 |
| 0.252747693 | -0.076769227 | 0.938807132 | 0.995078634 |
| 1.58821995 | 0.076755184 | 0.938818304 | 0.995078634 |
| 3.236229245 | 0.076741085 | 0.93882952 | 0.995078634 |
| 1.714404164 | 0.076704928 | 0.938858284 | 0.995078634 |
| 0.298445634 | 0.076677871 | 0.938879809 | 0.995078634 |
| 1.603466955 | -0.076658058 | 0.938895571 | 0.995078634 |
| 0.220231399 | 0.076443291 | 0.939066429 | 0.995078634 |
| 0.292155794 | 0.076398564 | 0.939102012 | 0.995078634 |
| 0.484427978 | 0.07639676 | 0.939103447 | 0.995078634 |
| 1.649650852 | 0.076363339 | 0.939130036 | 0.995078634 |
| 1.556781729 | -0.076346107 | 0.939143745 | 0.995078634 |
| 1.121705479 | -0.076337377 | 0.93915069 | 0.995078634 |
| 1.615054821 | -0.076334354 | 0.939153095 | 0.995078634 |
| 0.75368691 | 0.076230853 | 0.939235437 | 0.995078634 |
| 1.625767664 | 0.076198604 | 0.939261094 | 0.995078634 |
| 2.737466594 | -0.076136601 | 0.939310421 | 0.995078634 |
| 2.699741115 | 0.076124454 | 0.939320085 | 0.995078634 |
| 0.362668597 | 0.076114243 | 0.939328209 | 0.995078634 |
| 1.62799314 | 0.076079369 | 0.939355954 | 0.995078634 |
| 2.086404529 | 0.076063529 | 0.939368555 | 0.995078634 |
| 1.172309569 | 0.076061075 | 0.939370508 | 0.995078634 |
| 2.745517885 | -0.076052801 | 0.939377091 | 0.995078634 |
| 0.159676938 | 0.076032481 | 0.939393257 | 0.995078634 |
| 3.232526518 | -0.076027343 | 0.939397345 | 0.995078634 |
| 0.581088952 | 0.075981619 | 0.939433721 | 0.995078634 |
| 1.141644558 | 0.07596068 | 0.939450381 | 0.995078634 |
| 0.493816554 | 0.075956282 | 0.93945388 | 0.995078634 |

| | | | |
|---|---|---|---|
| 0.749094459 | 0.075866583 | 0.939525243 | 0.995078634 |
| 1.233091295 | -0.075860535 | 0.939530055 | 0.995078634 |
| 0.582069253 | -0.075847652 | 0.939540304 | 0.995078634 |
| 0.142155597 | 0.075829812 | 0.939554498 | 0.995078634 |
| 0.191538057 | -0.07582037 | 0.93956201 | 0.995078634 |
| 2.079326364 | 0.075817258 | 0.939564486 | 0.995078634 |
| 1.246759369 | -0.075807386 | 0.93957234 | 0.995078634 |
| 2.744872879 | 0.075750754 | 0.939617396 | 0.995078634 |
| 1.035930244 | -0.075745612 | 0.939621487 | 0.995078634 |
| 1.684235045 | 0.075742181 | 0.939624217 | 0.995078634 |
| 1.213498012 | 0.075713562 | 0.939646986 | 0.995078634 |
| 2.145745914 | 0.0756828 | 0.939671461 | 0.995078634 |
| 1.120214228 | -0.075652427 | 0.939695626 | 0.995078634 |
| 1.184713307 | -0.075645887 | 0.939700829 | 0.995078634 |
| 0.295483253 | -0.075613858 | 0.939726311 | 0.995078634 |
| 0.124515874 | 0.07557939 | 0.939753734 | 0.995078634 |
| 0.098364854 | -0.075578618 | 0.939754348 | 0.995078634 |
| 1.15085637 | -0.075563173 | 0.939766636 | 0.995078634 |
| 0.717174601 | -0.075548245 | 0.939778513 | 0.995078634 |
| 1.2146194 | 0.075532488 | 0.939791049 | 0.995078634 |
| 3.227609954 | 0.075497143 | 0.93981917 | 0.995082495 |
| 0.50548456 | 0.075437284 | 0.939866795 | 0.995105565 |
| 0.363010247 | 0.075381869 | 0.939910885 | 0.995105565 |
| 1.192948159 | 0.075369134 | 0.939921017 | 0.995105565 |
| 0.157112717 | -0.075346709 | 0.939938859 | 0.995105565 |
| 0.635494606 | -0.075282367 | 0.93999005 | 0.995133849 |
| 2.140799287 | 0.07518001 | 0.940071489 | 0.995151016 |
| 0.665705761 | 0.075133766 | 0.940108283 | 0.995151016 |
| 2.733100604 | -0.075118509 | 0.940120421 | 0.995151016 |
| 0.417782528 | -0.075112449 | 0.940125243 | 0.995151016 |
| 2.124199965 | 0.075078469 | 0.940152278 | 0.995151016 |
| 0.089756766 | -0.075036583 | 0.940185605 | 0.995151016 |
| 2.695824015 | -0.075000101 | 0.940214632 | 0.995151016 |
| 0.248935735 | 0.074980138 | 0.940230515 | 0.995151016 |
| 0.272652473 | 0.074922122 | 0.940276675 | 0.995151016 |
| 0.158854907 | -0.07492072 | 0.940277791 | 0.995151016 |
| 0.332206378 | 0.074913977 | 0.940283156 | 0.995151016 |
| 3.234619781 | -0.074892832 | 0.94029998 | 0.995151016 |
| 0.839702903 | -0.074817224 | 0.940360138 | 0.995177651 |
| 0.288347608 | -0.074791069 | 0.940380948 | 0.995177651 |
| 1.539888265 | -0.074768912 | 0.940398577 | 0.995177651 |
| 2.167094066 | 0.074698712 | 0.940454432 | 0.995210856 |
| 0.371650009 | -0.07466564 | 0.940480747 | 0.9952128 |
| 1.539399019 | 0.074500459 | 0.940612176 | 0.995263452 |
| 2.803585557 | 0.074469884 | 0.940636504 | 0.995263452 |

| | | | |
|---|---|---|---|
| 0.160265181 | -0.074373432 | 0.940713249 | 0.995263452 |
| 0.50779408 | -0.074369043 | 0.940716741 | 0.995263452 |
| 0.145479562 | 0.074366335 | 0.940718896 | 0.995263452 |
| 2.767617776 | 0.074204142 | 0.94084795 | 0.995263452 |
| 3.231197506 | -0.074189892 | 0.940859289 | 0.995263452 |
| 0.689601514 | -0.07408762 | 0.940940666 | 0.995263452 |
| 0.074879117 | 0.07407995 | 0.940946769 | 0.995263452 |
| 1.141944871 | 0.074079503 | 0.940947125 | 0.995263452 |
| 2.074589764 | -0.074059713 | 0.940962871 | 0.995263452 |
| 0.408243998 | 0.074046967 | 0.940973013 | 0.995263452 |
| 1.575875217 | 0.074021407 | 0.940993352 | 0.995263452 |
| 0.75921389 | -0.074008787 | 0.941003393 | 0.995263452 |
| 0.477020659 | -0.07399933 | 0.941010919 | 0.995263452 |
| 1.036068087 | -0.073950287 | 0.941049942 | 0.995263452 |
| 1.561183277 | -0.073916908 | 0.941076502 | 0.995263452 |
| 0.196447105 | -0.073909049 | 0.941082755 | 0.995263452 |
| 1.596831484 | 0.073841529 | 0.941136482 | 0.995263452 |
| 0.580456055 | 0.073830051 | 0.941145615 | 0.995263452 |
| 2.150735281 | 0.073786999 | 0.941179872 | 0.995263452 |
| 0.126332063 | -0.073785127 | 0.941181361 | 0.995263452 |
| 0.248324142 | 0.073775595 | 0.941188947 | 0.995263452 |
| 0.319601842 | -0.073737919 | 0.941218926 | 0.995263452 |
| 2.672244544 | 0.073735767 | 0.941220638 | 0.995263452 |
| 0.706906477 | -0.073682783 | 0.941262799 | 0.995263452 |
| 1.045429111 | 0.073612486 | 0.941318736 | 0.995263452 |
| 3.23241512 | 0.073569543 | 0.941352906 | 0.995263452 |
| 1.992919997 | 0.073525858 | 0.941387668 | 0.995263452 |
| 3.235810044 | 0.073508299 | 0.94140164 | 0.995263452 |
| 0.49488057 | -0.07350536 | 0.941403979 | 0.995263452 |
| 0.334846953 | 0.07349342 | 0.94141348 | 0.995263452 |
| 2.099614728 | 0.073472748 | 0.94142993 | 0.995263452 |
| 0.329813163 | -0.073402996 | 0.941485433 | 0.995263452 |
| 0.105662723 | 0.073285309 | 0.941579082 | 0.995263452 |
| 0.362581945 | 0.073281095 | 0.941582435 | 0.995263452 |
| 2.690041225 | -0.073258011 | 0.941600804 | 0.995263452 |
| 0.279116318 | -0.073228887 | 0.94162398 | 0.995263452 |
| 0.737122189 | -0.073212896 | 0.941636704 | 0.995263452 |
| 1.205270264 | -0.073175526 | 0.941666442 | 0.995263452 |
| 1.660169405 | -0.073156485 | 0.941681593 | 0.995263452 |
| 2.699549018 | 0.073138001 | 0.941696302 | 0.995263452 |
| 2.707933533 | -0.073119523 | 0.941711006 | 0.995263452 |
| 1.133061679 | -0.073073974 | 0.941747252 | 0.995263452 |
| 0.349012774 | -0.072998094 | 0.941807634 | 0.995263452 |
| 0.647738981 | -0.072977233 | 0.941824235 | 0.995263452 |
| 3.228790596 | 0.072970499 | 0.941829593 | 0.995263452 |

| | | | |
|---|---|---|---|
| 1.569701621 | -0.072958611 | 0.941839053 | 0.995263452 |
| 0.141556554 | -0.072937565 | 0.941855801 | 0.995263452 |
| 2.120515419 | 0.072884116 | 0.941898334 | 0.995263452 |
| 1.099214597 | 0.072857474 | 0.941919535 | 0.995263452 |
| 1.08541578 | 0.072854045 | 0.941922264 | 0.995263452 |
| 1.583728671 | 0.072840318 | 0.941933187 | 0.995263452 |
| 0.089313705 | 0.072799479 | 0.941965686 | 0.995263452 |
| 2.714650001 | -0.072764566 | 0.941993468 | 0.995263452 |
| 0.487575206 | 0.072752222 | 0.942003292 | 0.995263452 |
| 0.731684748 | 0.072714239 | 0.942033518 | 0.995263452 |
| 1.226174012 | 0.072677063 | 0.942063102 | 0.995263452 |
| 0.703034459 | 0.072644868 | 0.942088722 | 0.995263452 |
| 2.073449206 | -0.072634657 | 0.942096847 | 0.995263452 |
| 2.059821612 | 0.072579615 | 0.942140649 | 0.995263452 |
| 0.868202081 | -0.072527708 | 0.942181956 | 0.995263452 |
| 0.214531058 | 0.0725128 | 0.942193819 | 0.995263452 |
| 0.173237341 | 0.072487025 | 0.942214331 | 0.995263452 |
| 0.450745363 | -0.072479124 | 0.942220619 | 0.995263452 |
| 1.137617041 | 0.07247401 | 0.942224688 | 0.995263452 |
| 0.621062688 | -0.072349382 | 0.942323867 | 0.995263452 |
| 0.368029865 | 0.072330859 | 0.942338607 | 0.995263452 |
| 2.746777435 | -0.072324738 | 0.942343478 | 0.995263452 |
| 2.679426819 | 0.072316593 | 0.94234996 | 0.995263452 |
| 0.507550584 | -0.072283412 | 0.942376365 | 0.995263452 |
| 0.332099406 | -0.072281715 | 0.942377716 | 0.995263452 |
| 0.104288902 | 0.072256424 | 0.942397843 | 0.995263452 |
| 1.083219775 | -0.072225193 | 0.942422696 | 0.995263452 |
| 1.10696973 | 0.072212176 | 0.942433055 | 0.995263452 |
| 0.268625125 | -0.07220428 | 0.942439339 | 0.995263452 |
| 2.71106984 | -0.072191708 | 0.942449344 | 0.995263452 |
| 3.236777176 | -0.072152652 | 0.942480425 | 0.995263452 |
| 1.06549731 | 0.072117368 | 0.942508505 | 0.995263452 |
| 0.193203378 | 0.072017935 | 0.942587635 | 0.995263452 |
| 2.104266285 | 0.072006868 | 0.942596442 | 0.995263452 |
| 0.180819519 | 0.072005126 | 0.942597828 | 0.995263452 |
| 1.050446967 | -0.071987702 | 0.942611695 | 0.995263452 |
| 0.132353629 | -0.07198645 | 0.942612691 | 0.995263452 |
| 1.599013957 | 0.07197541 | 0.942621477 | 0.995263452 |
| 0.2291478 | 0.071941688 | 0.942648314 | 0.995263452 |
| 1.11982954 | 0.071929167 | 0.942658278 | 0.995263452 |
| 2.728002076 | -0.071739701 | 0.94280906 | 0.995316349 |
| 1.979162543 | -0.071645867 | 0.942883737 | 0.995316349 |
| 2.836838145 | -0.071644119 | 0.942885129 | 0.995316349 |
| 0.390354219 | 0.07160494 | 0.942916309 | 0.995316349 |
| 0.202982289 | -0.071550986 | 0.942959247 | 0.995316349 |

| | | | |
| --- | --- | --- | --- |
| 0.450504248 | -0.071502913 | 0.942997506 | 0.995316349 |
| 1.609301776 | -0.071494711 | 0.943004034 | 0.995316349 |
| 0.25543301 | 0.071487706 | 0.943009608 | 0.995316349 |
| 0.329860631 | -0.071432921 | 0.943053209 | 0.995316349 |
| 0.137233396 | -0.071430972 | 0.943054761 | 0.995316349 |
| 3.228685132 | 0.071408332 | 0.943072778 | 0.995316349 |
| 0.650516926 | 0.071372231 | 0.94310151 | 0.995316349 |
| 0.816823023 | 0.071353692 | 0.943116264 | 0.995316349 |
| 2.653830185 | 0.071314186 | 0.943147705 | 0.995316349 |
| 1.027143175 | -0.071303207 | 0.943156443 | 0.995316349 |
| 0.153471363 | 0.071224919 | 0.943218749 | 0.995316349 |
| 1.281259097 | -0.071210331 | 0.943230359 | 0.995316349 |
| 1.102253255 | -0.071166742 | 0.94326505 | 0.995316349 |
| 0.228643297 | -0.071139666 | 0.943286599 | 0.995316349 |
| 0.46026666 | -0.07113796 | 0.943287957 | 0.995316349 |
| 0.089149416 | 0.071130647 | 0.943293777 | 0.995316349 |
| 0.678565912 | -0.071121219 | 0.94330128 | 0.995316349 |
| 2.702252269 | 0.071086677 | 0.943328772 | 0.995316349 |
| 1.590628137 | 0.071082518 | 0.943332081 | 0.995316349 |
| 0.217160491 | 0.071072368 | 0.943340159 | 0.995316349 |
| 1.262388302 | -0.071066456 | 0.943344865 | 0.995316349 |
| 2.661756428 | 0.070845358 | 0.943520832 | 0.995323207 |
| 1.414702432 | 0.070833034 | 0.943530641 | 0.995323207 |
| 2.16551696 | 0.070829333 | 0.943533586 | 0.995323207 |
| 0.191992977 | -0.070743253 | 0.943602096 | 0.995323207 |
| 2.649916342 | 0.070659344 | 0.943668879 | 0.995323207 |
| 0.646272524 | 0.070582063 | 0.943730387 | 0.995323207 |
| 3.22977347 | -0.070524365 | 0.943776308 | 0.995323207 |
| 2.054842013 | -0.070517336 | 0.943781903 | 0.995323207 |
| 0.410260995 | -0.070509585 | 0.943788072 | 0.995323207 |
| 0.389678161 | -0.07047393 | 0.94381645 | 0.995323207 |
| 0.431094884 | 0.070440668 | 0.943842923 | 0.995323207 |
| 0.476906047 | 0.070404197 | 0.943871951 | 0.995323207 |
| 0.425473792 | -0.070347715 | 0.943916905 | 0.995323207 |
| 0.660616233 | -0.070317249 | 0.943941154 | 0.995323207 |
| 2.664195084 | -0.070262103 | 0.943985045 | 0.995323207 |
| 0.168807375 | 0.070253866 | 0.943991601 | 0.995323207 |
| 1.180823546 | 0.070223376 | 0.944015869 | 0.995323207 |
| 1.680408655 | -0.070208845 | 0.944027435 | 0.995323207 |
| 2.131390064 | -0.070188439 | 0.944043676 | 0.995323207 |
| 0.274921495 | 0.070150575 | 0.944073813 | 0.995323207 |
| 1.704210826 | -0.070129817 | 0.944090335 | 0.995323207 |
| 0.360496661 | -0.070117205 | 0.944100372 | 0.995323207 |
| 0.394820107 | 0.070109133 | 0.944106798 | 0.995323207 |
| 0.1609755 | -0.070094297 | 0.944118606 | 0.995323207 |

| | | | |
|---|---|---|---|
| 0.393666927 | 0.070079633 | 0.944130277 | 0.995323207 |
| 0.164381127 | -0.07005842 | 0.944147161 | 0.995323207 |
| 0.733951123 | -0.070011122 | 0.944184808 | 0.995323207 |
| 0.08973448 | -0.069985973 | 0.944204824 | 0.995323207 |
| 0.547701331 | 0.069933261 | 0.944246779 | 0.995323207 |
| 1.108691633 | -0.06991827 | 0.944258711 | 0.995323207 |
| 0.080625741 | -0.069915988 | 0.944260528 | 0.995323207 |
| 0.419507775 | 0.06990602 | 0.944268461 | 0.995323207 |
| 0.098490832 | -0.069893345 | 0.94427855 | 0.995323207 |
| 0.680100412 | 0.069854958 | 0.944309104 | 0.995323207 |
| 1.193416007 | 0.069853286 | 0.944310435 | 0.995323207 |
| 0.25208521 | -0.069833504 | 0.94432618 | 0.995323207 |
| 1.197045126 | -0.06977923 | 0.944369379 | 0.995323207 |
| 1.182088152 | -0.069763982 | 0.944381516 | 0.995323207 |
| 1.328957917 | 0.069677118 | 0.944450654 | 0.995323207 |
| 3.234136748 | 0.069610442 | 0.944503726 | 0.995323207 |
| 0.462530779 | 0.069595831 | 0.944515356 | 0.995323207 |
| 1.543854251 | -0.06956652 | 0.944538686 | 0.995323207 |
| 3.233485588 | 0.069458832 | 0.944624401 | 0.995323207 |
| 3.227574208 | 0.06941336 | 0.944660595 | 0.995323207 |
| 2.162532943 | -0.069397104 | 0.944673534 | 0.995323207 |
| 2.164649832 | -0.069384786 | 0.944683338 | 0.995323207 |
| 0.400352224 | 0.069373412 | 0.944692392 | 0.995323207 |
| 0.345201777 | 0.069367536 | 0.944697069 | 0.995323207 |
| 0.326313496 | -0.069316377 | 0.94473779 | 0.995323207 |
| 1.632158627 | 0.069289406 | 0.944759258 | 0.995323207 |
| 2.685481721 | 0.069188425 | 0.944839636 | 0.995323207 |
| 0.876742022 | 0.069143993 | 0.944875003 | 0.995323207 |
| 1.204112437 | 0.069113476 | 0.944899294 | 0.995323207 |
| 3.240062292 | 0.069107229 | 0.944904267 | 0.995323207 |
| 1.568824858 | 0.069105357 | 0.944905757 | 0.995323207 |
| 1.028254667 | -0.069101302 | 0.944908985 | 0.995323207 |
| 0.141350942 | -0.069050502 | 0.944949421 | 0.995323207 |
| 0.462570514 | 0.06903011 | 0.944965653 | 0.995323207 |
| 2.704302745 | 0.068971314 | 0.945012453 | 0.995323207 |
| 2.12032245 | -0.068941953 | 0.945035824 | 0.995323207 |
| 0.850960914 | -0.068893006 | 0.945074786 | 0.995323207 |
| 0.891812545 | 0.068842235 | 0.945115199 | 0.995323207 |
| 1.303804611 | -0.06884214 | 0.945115275 | 0.995323207 |
| 2.084397496 | -0.06883667 | 0.945119629 | 0.995323207 |
| 2.06870357 | 0.068795964 | 0.945152031 | 0.995323207 |
| 1.961113885 | -0.068789238 | 0.945157385 | 0.995323207 |
| 1.581548878 | -0.06874178 | 0.945195162 | 0.995323207 |
| 2.712112076 | 0.068722786 | 0.945210281 | 0.995323207 |
| 0.154731365 | 0.068710904 | 0.945219739 | 0.995323207 |

| | | | |
|---|---|---|---|
| 0.280445763 | -0.068693899 | 0.945233275 | 0.995323207 |
| 0.274281118 | -0.068560848 | 0.945339184 | 0.995323207 |
| 2.059698648 | 0.068554119 | 0.94534454 | 0.995323207 |
| 0.138497381 | 0.06853162 | 0.94536245 | 0.995323207 |
| 0.595107616 | 0.068477903 | 0.945405209 | 0.995323207 |
| 1.661775312 | 0.068448209 | 0.945428846 | 0.995323207 |
| 1.598700808 | 0.068404567 | 0.945463586 | 0.995323207 |
| 0.323715194 | 0.06837056 | 0.945490656 | 0.995323207 |
| 0.19648836 | -0.068361758 | 0.945497663 | 0.995323207 |
| 2.718325681 | -0.068354378 | 0.945503538 | 0.995323207 |
| 0.227534318 | 0.068349607 | 0.945507336 | 0.995323207 |
| 0.079860392 | -0.068320482 | 0.94553052 | 0.995323207 |
| 0.56795203 | 0.06831081 | 0.945538219 | 0.995323207 |
| 0.436678356 | -0.068239277 | 0.945595161 | 0.995323207 |
| 1.567221519 | 0.068236602 | 0.945597291 | 0.995323207 |
| 0.121190977 | -0.068192773 | 0.94563218 | 0.995323207 |
| 0.179846211 | -0.068190861 | 0.945633702 | 0.995323207 |
| 0.613286763 | 0.068186674 | 0.945637035 | 0.995323207 |
| 2.653210352 | 0.068182719 | 0.945640183 | 0.995323207 |
| 0.509754029 | 0.068128101 | 0.945683661 | 0.995323207 |
| 0.120886423 | -0.068084683 | 0.945718224 | 0.995323207 |
| 2.719218029 | 0.06805057 | 0.945745378 | 0.995323207 |
| 2.719218029 | 0.06805057 | 0.945745378 | 0.995323207 |
| 0.609964677 | 0.068044816 | 0.945749959 | 0.995323207 |
| 0.088113608 | -0.068014014 | 0.945774478 | 0.995323207 |
| 3.238025875 | 0.067989175 | 0.945794252 | 0.995323207 |
| 0.343586416 | -0.06795238 | 0.945823542 | 0.995323207 |
| 0.191245731 | 0.067907414 | 0.945859337 | 0.995323207 |
| 3.230753564 | 0.067893334 | 0.945870545 | 0.995323207 |
| 0.328564904 | -0.067892766 | 0.945870997 | 0.995323207 |
| 0.604812052 | 0.067879718 | 0.945881384 | 0.995323207 |
| 2.736685944 | 0.067800588 | 0.945944375 | 0.995323207 |
| 2.774536154 | 0.067750554 | 0.945984206 | 0.995323207 |
| 0.702145043 | 0.06770365 | 0.946021543 | 0.995323207 |
| 0.460569426 | -0.067676393 | 0.946043242 | 0.995323207 |
| 0.676726134 | -0.067674693 | 0.946044595 | 0.995323207 |
| 0.403177317 | -0.067669756 | 0.946048526 | 0.995323207 |
| 2.782743608 | 0.067645515 | 0.946067823 | 0.995323207 |
| 0.285129738 | 0.06762945 | 0.946080611 | 0.995323207 |
| 0.322142186 | 0.067568427 | 0.94612919 | 0.995323207 |
| 1.647599022 | 0.067419391 | 0.946247833 | 0.995323207 |
| 1.621404274 | -0.067414691 | 0.946251574 | 0.995323207 |
| 3.229223335 | -0.067395354 | 0.946266968 | 0.995323207 |
| 1.633578251 | 0.067384351 | 0.946275727 | 0.995323207 |
| 0.244870656 | 0.067371091 | 0.946286283 | 0.995323207 |

| | | | |
|---|---|---|---|
| 0.164255843 | 0.067361967 | 0.946293547 | 0.995323207 |
| 0.527028609 | -0.067328186 | 0.946320439 | 0.995323207 |
| 0.527028609 | -0.067328186 | 0.946320439 | 0.995323207 |
| 0.32601253 | 0.067304472 | 0.946339317 | 0.995323207 |
| 0.619919851 | 0.067274427 | 0.946363235 | 0.995323207 |
| 0.536954182 | 0.067273676 | 0.946363833 | 0.995323207 |
| 0.422797683 | -0.067273318 | 0.946364118 | 0.995323207 |
| 1.131302252 | 0.067245181 | 0.946386517 | 0.995323207 |
| 2.085747331 | 0.067239926 | 0.946390701 | 0.995323207 |
| 0.446689948 | -0.067204362 | 0.946419012 | 0.995323207 |
| 0.652936466 | -0.067141318 | 0.946469201 | 0.995323207 |
| 2.133214564 | 0.067129746 | 0.946478414 | 0.995323207 |
| 0.157089367 | 0.067124308 | 0.946482742 | 0.995323207 |
| 0.249402295 | -0.067121657 | 0.946484853 | 0.995323207 |
| 0.255341125 | -0.067046278 | 0.946544862 | 0.995340568 |
| 1.090675747 | 0.067039417 | 0.946550323 | 0.995340568 |
| 2.723127117 | -0.066968842 | 0.946606508 | 0.995368319 |
| 0.371070591 | 0.066917465 | 0.946647409 | 0.995368319 |
| 2.695498912 | -0.066912252 | 0.946651559 | 0.995368319 |
| 0.400757606 | 0.06686268 | 0.946691023 | 0.995368319 |
| 0.655748037 | 0.066852507 | 0.946699122 | 0.995368319 |
| 0.637899657 | 0.066772211 | 0.946763046 | 0.995383213 |
| 0.567794654 | 0.066732381 | 0.946794756 | 0.995383213 |
| 1.611393079 | 0.066690566 | 0.946828044 | 0.995383213 |
| 0.21876209 | -0.066680789 | 0.946835828 | 0.995383213 |
| 0.165946192 | 0.066626803 | 0.946878808 | 0.995383213 |
| 1.124512773 | -0.066622278 | 0.94688241 | 0.995383213 |
| 0.217084285 | -0.066617002 | 0.94688661 | 0.995383213 |
| 1.111775051 | -0.066553598 | 0.946937087 | 0.995383213 |
| 0.347480688 | -0.066550105 | 0.946939868 | 0.995383213 |
| 0.565070862 | 0.066527197 | 0.946958106 | 0.995383213 |
| 0.19087631 | -0.066452782 | 0.947017349 | 0.995412875 |
| 1.072788604 | 0.066430246 | 0.947035291 | 0.995412875 |
| 0.351459544 | -0.066386633 | 0.947070012 | 0.995423637 |
| 0.230161858 | -0.066260715 | 0.94717026 | 0.995503268 |
| 0.23367906 | 0.066217013 | 0.947205052 | 0.995514101 |
| 1.298924402 | 0.066093268 | 0.947303571 | 0.995583512 |
| 0.146255266 | -0.066069286 | 0.947322664 | 0.995583512 |
| 0.866361473 | 0.066030093 | 0.947353867 | 0.995583512 |
| 3.233189833 | -0.065975527 | 0.94739731 | 0.995583512 |
| 0.59993849 | 0.06595553 | 0.94741323 | 0.995583512 |
| 0.178243719 | 0.065915192 | 0.947445345 | 0.995583512 |
| 2.11996771 | -0.065892192 | 0.947463657 | 0.995583512 |
| 0.669853665 | -0.065888007 | 0.947466989 | 0.995583512 |
| 0.409163604 | -0.06581838 | 0.947522423 | 0.995591079 |

| | | | |
|---|---|---|---|
| 1.040499693 | 0.065794126 | 0.947541733 | 0.995591079 |
| 0.221989805 | 0.065781063 | 0.947552133 | 0.995591079 |
| 1.138629206 | 0.065755936 | 0.947572138 | 0.995591079 |
| 0.398047306 | 0.065675327 | 0.947636316 | 0.995600246 |
| 0.307587691 | 0.06563574 | 0.947667834 | 0.995600246 |
| 1.647989249 | -0.065629348 | 0.947672923 | 0.995600246 |
| 0.654227949 | -0.065620415 | 0.947680036 | 0.995600246 |
| 1.048868713 | -0.065579803 | 0.947712369 | 0.995600246 |
| 0.130074728 | 0.06556044 | 0.947727786 | 0.995600246 |
| 0.580483098 | -0.065411742 | 0.947846175 | 0.995631789 |
| 0.41053188 | -0.065396236 | 0.947858521 | 0.995631789 |
| 0.468322119 | -0.065355809 | 0.947890708 | 0.995631789 |
| 0.631299272 | -0.065328373 | 0.947912552 | 0.995631789 |
| 0.267998881 | -0.06527683 | 0.94795359 | 0.995631789 |
| 0.140021856 | -0.065197381 | 0.948016846 | 0.995631789 |
| 3.228856673 | 0.065138641 | 0.948063615 | 0.995631789 |
| 2.121094295 | 0.065125091 | 0.948074403 | 0.995631789 |
| 0.57246682 | 0.065115891 | 0.948081728 | 0.995631789 |
| 0.460436009 | 0.065113321 | 0.948083775 | 0.995631789 |
| 1.633996964 | 0.065084066 | 0.948107067 | 0.995631789 |
| 1.660623122 | -0.065064683 | 0.9481225 | 0.995631789 |
| 3.227222163 | -0.065059417 | 0.948126692 | 0.995631789 |
| 3.23395103 | 0.065026643 | 0.948152787 | 0.995631789 |
| 2.084972576 | -0.065015788 | 0.94816143 | 0.995631789 |
| 0.651191689 | -0.065014918 | 0.948162123 | 0.995631789 |
| 2.749095803 | -0.064999865 | 0.948174108 | 0.995631789 |
| 3.23119011 | 0.064960198 | 0.948205691 | 0.995639239 |
| 0.096852241 | -0.064913218 | 0.948243096 | 0.995652109 |
| 0.367750317 | 0.064875396 | 0.94827321 | 0.995652109 |
| 1.131802545 | -0.064852534 | 0.948291413 | 0.995652109 |
| 0.179325233 | 0.064774 | 0.948353943 | 0.995668606 |
| 2.088907431 | -0.064731406 | 0.948387857 | 0.995668606 |
| 2.05221874 | 0.064714215 | 0.948401545 | 0.995668606 |
| 0.420929723 | -0.064709774 | 0.94840508 | 0.995668606 |
| 0.644725187 | 0.064586241 | 0.94850344 | 0.995701433 |
| 0.421789392 | -0.064495092 | 0.948576015 | 0.995701433 |
| 0.28180205 | 0.064475292 | 0.94859178 | 0.995701433 |
| 1.621567738 | 0.064464675 | 0.948600234 | 0.995701433 |
| 1.088808844 | -0.064447939 | 0.94861356 | 0.995701433 |
| 2.085257778 | -0.064443832 | 0.94861683 | 0.995701433 |
| 1.326974962 | -0.064387459 | 0.948661716 | 0.995701433 |
| 0.69064093 | -0.064376133 | 0.948670734 | 0.995701433 |
| 1.084997796 | 0.064359972 | 0.948683602 | 0.995701433 |
| 1.677217198 | -0.064333625 | 0.94870458 | 0.995701433 |
| 1.608622454 | -0.064332174 | 0.948705736 | 0.995701433 |

| | | | |
|---|---|---|---|
| 0.526764073 | -0.064235305 | 0.948782866 | 0.995716877 |
| 2.751980976 | 0.064232301 | 0.948785258 | 0.995716877 |
| 0.717921968 | -0.064214363 | 0.948799541 | 0.995716877 |
| 1.282947862 | -0.064190664 | 0.948818411 | 0.995716877 |
| 0.434467053 | -0.064093585 | 0.94889571 | 0.995741931 |
| 0.216931049 | -0.064043013 | 0.948935978 | 0.995741931 |
| 2.157926288 | 0.064004974 | 0.948966266 | 0.995741931 |
| 0.35779631 | 0.063998378 | 0.948971519 | 0.995741931 |
| 3.22992253 | -0.063995789 | 0.94897358 | 0.995741931 |
| 0.20413223 | 0.063976135 | 0.948989229 | 0.995741931 |
| 2.691013019 | -0.06387591 | 0.949069034 | 0.995795165 |
| 0.574491367 | -0.063850901 | 0.949088947 | 0.995795165 |
| 0.085608205 | 0.063687347 | 0.94921918 | 0.995894697 |
| 3.22907974 | -0.063642726 | 0.94925471 | 0.995894697 |
| 0.117330646 | -0.063583069 | 0.949302213 | 0.995894697 |
| 0.570746814 | 0.063581073 | 0.949303803 | 0.995894697 |
| 0.201437139 | -0.063548604 | 0.949329657 | 0.995894697 |
| 2.685621912 | -0.063547196 | 0.949330778 | 0.995894697 |
| 0.150430608 | 0.063483776 | 0.949381278 | 0.995909662 |
| 0.407684308 | -0.063467758 | 0.949394033 | 0.995909662 |
| 0.291214036 | 0.063433042 | 0.949421677 | 0.995910893 |
| 3.23727589 | -0.063393287 | 0.949453332 | 0.995910893 |
| 0.44811553 | 0.063373999 | 0.949468691 | 0.995910893 |
| 3.232794506 | -0.063320393 | 0.949511377 | 0.995929974 |
| 0.308502707 | 0.063273742 | 0.949548525 | 0.995943245 |
| 0.550596082 | 0.063221945 | 0.94958977 | 0.995960812 |
| 0.702069998 | 0.063144181 | 0.949651693 | 0.99596131 |
| 1.617892447 | -0.063138993 | 0.949655824 | 0.99596131 |
| 3.231526062 | -0.063129061 | 0.949663733 | 0.99596131 |
| 1.075861284 | -0.063066767 | 0.949713338 | 0.995987642 |
| 0.637308078 | -0.062922351 | 0.949828337 | 0.996052442 |
| 0.202507158 | -0.062883824 | 0.949859016 | 0.996052442 |
| 1.218534231 | 0.062754942 | 0.949961646 | 0.996052442 |
| 0.540133461 | -0.062721906 | 0.949987954 | 0.996052442 |
| 0.19369387 | -0.062719595 | 0.949989794 | 0.996052442 |
| 0.309445167 | -0.06266638 | 0.950032169 | 0.996052442 |
| 0.193363552 | 0.062660795 | 0.950036617 | 0.996052442 |
| 0.080061635 | -0.062647759 | 0.950046998 | 0.996052442 |
| 0.332453505 | -0.062614494 | 0.950073487 | 0.996052442 |
| 0.074657139 | -0.062603583 | 0.950082176 | 0.996052442 |
| 0.702455558 | 0.062581161 | 0.950100031 | 0.996052442 |
| 0.639792347 | 0.062575598 | 0.950104461 | 0.996052442 |
| 0.29841278 | -0.062528802 | 0.950141726 | 0.996052442 |
| 2.715990792 | -0.062517657 | 0.950150601 | 0.996052442 |
| 2.135522601 | -0.06249796 | 0.950166286 | 0.996052442 |

| | | | |
|---|---|---|---|
| 3.23962506 | 0.062496938 | 0.9501671 | 0.996052442 |
| 2.681681919 | -0.062432875 | 0.950218115 | 0.996072698 |
| 1.024104581 | 0.062411144 | 0.950235421 | 0.996072698 |
| 2.72600891 | 0.062366845 | 0.950270697 | 0.996075603 |
| 1.575737436 | -0.062316357 | 0.950310903 | 0.996075603 |
| 0.784208107 | -0.062253112 | 0.950361267 | 0.996075603 |
| 0.235355839 | 0.06225208 | 0.950362089 | 0.996075603 |
| 0.412013378 | 0.062232615 | 0.95037759 | 0.996075603 |
| 3.232920955 | -0.062223077 | 0.950385185 | 0.996075603 |
| 0.285389617 | -0.062191662 | 0.950410202 | 0.996076146 |
| 0.108426245 | 0.062139708 | 0.950451576 | 0.996093831 |
| 2.689659983 | 0.062077308 | 0.950501268 | 0.996108273 |
| 0.207157415 | 0.062033377 | 0.950536252 | 0.996108273 |
| 0.315354514 | -0.061968678 | 0.950587775 | 0.996108273 |
| 1.640209709 | -0.06195948 | 0.9505951 | 0.996108273 |
| 2.790106213 | -0.061947778 | 0.950604419 | 0.996108273 |
| 0.621993228 | -0.061919821 | 0.950626683 | 0.996108273 |
| 0.277418273 | 0.061907049 | 0.950636854 | 0.996108273 |
| 3.230545232 | -0.061875782 | 0.950661754 | 0.996108692 |
| 0.325462711 | 0.061807469 | 0.950716155 | 0.9961338 |
| 0.142495543 | 0.061784162 | 0.950734716 | 0.9961338 |
| 1.547404363 | -0.061646836 | 0.950844078 | 0.996181648 |
| 0.26664278 | 0.061636956 | 0.950851946 | 0.996181648 |
| 1.595072559 | -0.061585285 | 0.950893095 | 0.996181648 |
| 2.716999656 | 0.061512088 | 0.950951388 | 0.996181648 |
| 3.234336921 | -0.061439353 | 0.951009312 | 0.996181648 |
| 0.602434938 | -0.061439089 | 0.951009522 | 0.996181648 |
| 0.381455335 | -0.06137612 | 0.95105967 | 0.996181648 |
| 2.718882072 | -0.061356948 | 0.951074939 | 0.996181648 |
| 1.074382378 | -0.061342095 | 0.951086767 | 0.996181648 |
| 0.190841327 | 0.061340538 | 0.951088007 | 0.996181648 |
| 1.145701261 | 0.061339551 | 0.951088793 | 0.996181648 |
| 0.144081261 | -0.061321795 | 0.951102934 | 0.996181648 |
| 0.336329555 | 0.061301554 | 0.951119053 | 0.996181648 |
| 0.457543819 | -0.061248117 | 0.95116161 | 0.996181648 |
| 0.33148385 | -0.061239515 | 0.951168461 | 0.996181648 |
| 2.088091293 | -0.061234558 | 0.951172408 | 0.996181648 |
| 0.19870744 | -0.061139749 | 0.951247913 | 0.996189447 |
| 2.789405652 | 0.061119628 | 0.951263937 | 0.996189447 |
| 0.072595416 | 0.061027801 | 0.951337068 | 0.996189447 |
| 2.099778083 | 0.060953962 | 0.951395874 | 0.996189447 |
| 0.521194925 | -0.060927917 | 0.951416616 | 0.996189447 |
| 0.104589401 | -0.060919953 | 0.951422959 | 0.996189447 |
| 1.504857735 | -0.060911147 | 0.951429972 | 0.996189447 |
| 1.613545896 | -0.060911143 | 0.951429975 | 0.996189447 |

| | | | |
|---|---|---|---|
| 0.566642238 | -0.060907563 | 0.951432826 | 0.996189447 |
| 2.687819265 | 0.060900227 | 0.951438669 | 0.996189447 |
| 0.434022064 | -0.060874088 | 0.951459486 | 0.996189447 |
| 1.299460183 | 0.060851706 | 0.951477311 | 0.996189447 |
| 1.600825187 | -0.060822406 | 0.951500646 | 0.996189447 |
| 0.067577669 | 0.060794491 | 0.951522878 | 0.996189447 |
| 2.699410459 | 0.060716154 | 0.951585267 | 0.996202021 |
| 0.747125107 | -0.060705103 | 0.951594068 | 0.996202021 |
| 0.269709473 | 0.060687114 | 0.951608394 | 0.996202021 |
| 0.418430647 | 0.060612686 | 0.95166767 | 0.996204533 |
| 0.385894587 | 0.060581605 | 0.951692423 | 0.996204533 |
| 0.725781889 | -0.060568134 | 0.951703152 | 0.996204533 |
| 0.425821865 | 0.060554762 | 0.951713802 | 0.996204533 |
| 0.551804781 | -0.060525808 | 0.951736862 | 0.996204533 |
| 0.085060466 | -0.060449689 | 0.951797485 | 0.996204533 |
| 0.324126626 | 0.060444402 | 0.951801696 | 0.996204533 |
| 0.53710001 | 0.060376683 | 0.951855629 | 0.996204533 |
| 0.332918244 | -0.060368435 | 0.951862198 | 0.996204533 |
| 0.240990406 | 0.060366053 | 0.951864095 | 0.996204533 |
| 2.731729211 | 0.060345685 | 0.951880317 | 0.996204533 |
| 1.129751525 | 0.060277104 | 0.951934937 | 0.996214218 |
| 2.156292643 | 0.060204984 | 0.951992376 | 0.996214218 |
| 0.518864035 | -0.060204654 | 0.951992639 | 0.996214218 |
| 0.246648459 | 0.060165509 | 0.952023816 | 0.996214218 |
| 0.184126529 | 0.060149027 | 0.952036943 | 0.996214218 |
| 2.684725067 | 0.060092167 | 0.952082228 | 0.996214218 |
| 3.233733544 | 0.060089268 | 0.952084538 | 0.996214218 |
| 0.12709885 | -0.060080968 | 0.952091148 | 0.996214218 |
| 0.406356302 | -0.060044264 | 0.952120381 | 0.996214218 |
| 0.116698126 | -0.060026419 | 0.952134593 | 0.996214218 |
| 0.625876957 | -0.059988669 | 0.952164659 | 0.996220039 |
| 2.689303966 | -0.059930487 | 0.952210999 | 0.996242886 |
| 0.274774135 | -0.059840008 | 0.952283061 | 0.996292643 |
| 0.604415937 | -0.059774748 | 0.952335038 | 0.996295887 |
| 0.174086281 | -0.059722561 | 0.952376602 | 0.996295887 |
| 1.022029094 | -0.059694506 | 0.952398947 | 0.996295887 |
| 0.906511964 | -0.059651389 | 0.952433288 | 0.996295887 |
| 0.084758366 | 0.059578282 | 0.952491516 | 0.996295887 |
| 0.114121494 | -0.059539204 | 0.952522641 | 0.996295887 |
| 0.240497537 | -0.059538103 | 0.952523517 | 0.996295887 |
| 1.079916364 | 0.059532184 | 0.952528231 | 0.996295887 |
| 0.365738938 | -0.059511375 | 0.952544806 | 0.996295887 |
| 2.089151692 | 0.059490254 | 0.952561628 | 0.996295887 |
| 2.089151692 | 0.059490254 | 0.952561628 | 0.996295887 |
| 1.618708868 | -0.059421826 | 0.952616129 | 0.996295887 |

| | | | |
|---|---|---|---|
| 1.652669222 | -0.059404312 | 0.952630079 | 0.996295887 |
| 1.165204726 | -0.059347535 | 0.9526753 | 0.996295887 |
| 0.214714098 | -0.059346664 | 0.952675994 | 0.996295887 |
| 1.6532638 | -0.059327644 | 0.952691143 | 0.996295887 |
| 0.240071956 | 0.059313091 | 0.952702735 | 0.996295887 |
| 1.676044442 | -0.059222681 | 0.952774744 | 0.996337929 |
| 0.349798413 | 0.059190409 | 0.952800449 | 0.996337929 |
| 1.556667394 | -0.059105677 | 0.952867937 | 0.996337929 |
| 3.231714538 | -0.059090335 | 0.952880156 | 0.996337929 |
| 0.219666108 | -0.059086107 | 0.952883524 | 0.996337929 |
| 2.789774656 | -0.059078015 | 0.952889969 | 0.996337929 |
| 0.439443144 | -0.059037249 | 0.952922439 | 0.996346257 |
| 0.124367776 | -0.058975263 | 0.952971811 | 0.996358852 |
| 0.185258219 | -0.058931926 | 0.953006329 | 0.996358852 |
| 0.228672339 | -0.058929824 | 0.953008003 | 0.996358852 |
| 1.297196311 | -0.058819254 | 0.953096073 | 0.99637679 |
| 0.353836825 | -0.058774985 | 0.953131333 | 0.99637679 |
| 0.525911155 | 0.058750177 | 0.953151093 | 0.99637679 |
| 0.301125786 | -0.058720561 | 0.953174682 | 0.99637679 |
| 1.605366707 | 0.058717786 | 0.953176892 | 0.99637679 |
| 0.328528992 | 0.058693603 | 0.953196154 | 0.99637679 |
| 1.665573975 | 0.058668224 | 0.953216369 | 0.99637679 |
| 0.34337846 | 0.058627162 | 0.953249076 | 0.99637679 |
| 0.14208738 | -0.058590592 | 0.953278205 | 0.99637679 |
| 1.079841595 | -0.058576236 | 0.953289639 | 0.99637679 |
| 3.228971445 | 0.058552589 | 0.953308475 | 0.99637679 |
| 2.164532941 | -0.058539078 | 0.953319236 | 0.99637679 |
| 0.264079463 | 0.058455036 | 0.953386177 | 0.99642114 |
| 0.311435634 | -0.058382131 | 0.953444248 | 0.996432693 |
| 2.691311708 | 0.058353138 | 0.953467342 | 0.996432693 |
| 0.127807037 | 0.058341795 | 0.953476377 | 0.996432693 |
| 2.792758042 | 0.058318085 | 0.953495262 | 0.996432693 |
| 0.323636381 | 0.058276863 | 0.953528096 | 0.996441395 |
| 0.336919975 | 0.058238029 | 0.953559029 | 0.996448108 |
| 2.675745471 | 0.058113887 | 0.953657913 | 0.996510575 |
| 0.156765292 | 0.058101442 | 0.953667826 | 0.996510575 |
| 1.199326611 | -0.058056605 | 0.95370354 | 0.996512137 |
| 1.07134958 | -0.058015706 | 0.953736118 | 0.996512137 |
| 0.327042684 | -0.057998675 | 0.953749684 | 0.996512137 |
| 0.27604017 | 0.057976485 | 0.953767359 | 0.996512137 |
| 0.281127856 | -0.057922936 | 0.953810014 | 0.996531094 |
| 0.381891984 | -0.057864337 | 0.95385669 | 0.996554253 |
| 3.235821687 | -0.05778499 | 0.953919895 | 0.996582712 |
| 2.163251638 | -0.057758891 | 0.953940683 | 0.996582712 |
| 1.211155382 | -0.057735589 | 0.953959245 | 0.996582712 |

| | | | |
|---|---|---|---|
| 1.19886089 | -0.057707053 | 0.953981976 | 0.996582712 |
| 0.233125634 | 0.057569363 | 0.954091654 | 0.996607041 |
| 0.173450387 | 0.057566248 | 0.954094135 | 0.996607041 |
| 0.298991126 | 0.057546652 | 0.954109744 | 0.996607041 |
| 1.150113008 | 0.057546369 | 0.95410997 | 0.996607041 |
| 0.392562621 | 0.057520955 | 0.954130214 | 0.996607041 |
| 0.458408457 | 0.05744298 | 0.954192327 | 0.996607041 |
| 0.065021988 | -0.057442143 | 0.954192993 | 0.996607041 |
| 0.377882152 | 0.057431639 | 0.95420136 | 0.996607041 |
| 0.161678117 | 0.057381699 | 0.954241141 | 0.996611002 |
| 0.096052387 | 0.057365335 | 0.954254176 | 0.996611002 |
| 0.180349486 | 0.057318235 | 0.954291695 | 0.996615864 |
| 2.672747801 | -0.057297946 | 0.954307856 | 0.996615864 |
| 1.20895637 | 0.057042562 | 0.954511291 | 0.996637202 |
| 0.673795582 | -0.057039007 | 0.954514122 | 0.996637202 |
| 0.49304829 | 0.057028478 | 0.95452251 | 0.996637202 |
| 0.42049144 | 0.057027233 | 0.954523501 | 0.996637202 |
| 1.139000757 | 0.057017154 | 0.95453153 | 0.996637202 |
| 0.423961531 | 0.056994585 | 0.954549509 | 0.996637202 |
| 0.221466583 | 0.056976732 | 0.95456373 | 0.996637202 |
| 0.356983833 | 0.056964738 | 0.954573285 | 0.996637202 |
| 2.679793614 | -0.056897167 | 0.954627111 | 0.996637202 |
| 2.701881853 | -0.056895232 | 0.954628653 | 0.996637202 |
| 0.570073997 | -0.056808702 | 0.954697582 | 0.996637202 |
| 0.133302089 | -0.056779854 | 0.954720562 | 0.996637202 |
| 0.586356689 | -0.05677801 | 0.954722031 | 0.996637202 |
| 0.193041188 | 0.056772361 | 0.954726531 | 0.996637202 |
| 1.622778462 | -0.056754987 | 0.954740371 | 0.996637202 |
| 0.278407089 | -0.056753509 | 0.954741549 | 0.996637202 |
| 2.127999184 | 0.056749171 | 0.954745004 | 0.996637202 |
| 2.14051636 | -0.056654569 | 0.954820364 | 0.996658776 |
| 1.630069231 | 0.056633293 | 0.954837313 | 0.996658776 |
| 1.068068985 | -0.056618792 | 0.954848865 | 0.996658776 |
| 0.343558223 | 0.056600138 | 0.954863725 | 0.996658776 |
| 3.234502632 | -0.056553084 | 0.954901208 | 0.996672314 |
| 1.108197756 | -0.056466673 | 0.954970044 | 0.996718574 |
| 3.233461409 | 0.056433447 | 0.954996513 | 0.996720613 |
| 0.43379426 | 0.056393424 | 0.955028395 | 0.996725516 |
| 2.709388866 | 0.056366002 | 0.95505024 | 0.996725516 |
| 1.624622337 | -0.056320658 | 0.955086362 | 0.996736398 |
| 0.150633215 | -0.056266175 | 0.955129765 | 0.996736398 |
| 2.748536581 | 0.056224881 | 0.95516266 | 0.996736398 |
| 3.227582073 | 0.056213576 | 0.955171666 | 0.996736398 |
| 0.166368722 | -0.056199044 | 0.955183243 | 0.996736398 |
| 2.729074511 | 0.056140408 | 0.955229953 | 0.996759559 |

| | | | |
|---|---|---|---|
| 3.235034522 | 0.055982437 | 0.955355798 | 0.996767613 |
| 1.63980405 | -0.055922371 | 0.955403649 | 0.996767613 |
| 1.164378746 | 0.055915891 | 0.955408811 | 0.996767613 |
| 2.740548644 | -0.055912204 | 0.955411748 | 0.996767613 |
| 0.147072333 | 0.055849729 | 0.955461518 | 0.996767613 |
| 2.135396594 | -0.055833071 | 0.955474789 | 0.996767613 |
| 1.636260608 | -0.055832521 | 0.955475227 | 0.996767613 |
| 0.309546786 | -0.055761398 | 0.955531887 | 0.996767613 |
| 0.723682453 | -0.05569085 | 0.955588089 | 0.996767613 |
| 2.095168371 | 0.055656306 | 0.955615608 | 0.996767613 |
| 3.237234555 | -0.055625655 | 0.955640026 | 0.996767613 |
| 2.104837492 | 0.055539565 | 0.95570861 | 0.996767613 |
| 0.233041208 | 0.055488485 | 0.955749303 | 0.996767613 |
| 0.213534845 | 0.055478658 | 0.955757132 | 0.996767613 |
| 2.705583277 | 0.05544451 | 0.955784336 | 0.996767613 |
| 2.705583277 | 0.05544451 | 0.955784336 | 0.996767613 |
| 2.705583277 | 0.05544451 | 0.955784336 | 0.996767613 |
| 2.705583277 | 0.05544451 | 0.955784336 | 0.996767613 |
| 2.705583277 | 0.05544451 | 0.955784336 | 0.996767613 |
| 0.077439675 | -0.055359624 | 0.955851962 | 0.996767613 |
| 0.135387135 | -0.055346155 | 0.955862692 | 0.996767613 |
| 2.123175537 | -0.055340623 | 0.955867099 | 0.996767613 |
| 1.127324498 | -0.055322971 | 0.955881162 | 0.996767613 |
| 0.189115678 | -0.055318936 | 0.955884377 | 0.996767613 |
| 3.232100904 | 0.055305544 | 0.955895045 | 0.996767613 |
| 1.074141014 | 0.055298943 | 0.955900305 | 0.996767613 |
| 1.180027641 | 0.055276193 | 0.955918429 | 0.996767613 |
| 0.577969106 | 0.055257197 | 0.955933562 | 0.996767613 |
| 3.235731382 | 0.055238279 | 0.955948633 | 0.996767613 |
| 2.691376331 | 0.055156324 | 0.956013924 | 0.996774305 |
| 0.699418046 | 0.055143379 | 0.956024238 | 0.996774305 |
| 2.111097207 | 0.055137903 | 0.9560286 | 0.996774305 |
| 0.405277411 | 0.05510561 | 0.956054327 | 0.996775568 |
| 0.461123188 | -0.055074071 | 0.956079453 | 0.996776204 |
| 0.59359391 | -0.055001702 | 0.956137108 | 0.996796889 |
| 0.329973635 | 0.054953849 | 0.956175231 | 0.996796889 |
| 0.488680368 | -0.054953108 | 0.956175822 | 0.996796889 |
| 0.118285707 | -0.054917967 | 0.956203818 | 0.996796889 |
| 0.521036265 | -0.0548953 | 0.956221876 | 0.996796889 |
| 0.451894606 | 0.054851617 | 0.956256678 | 0.99680761 |
| 0.381151971 | -0.054759938 | 0.956329718 | 0.996846879 |
| 2.713189597 | 0.054724214 | 0.956358179 | 0.996846879 |
| 0.316706522 | -0.054701746 | 0.956376078 | 0.996846879 |
| 0.156187364 | 0.054681233 | 0.956392421 | 0.996846879 |
| 2.135698886 | 0.054632821 | 0.956430991 | 0.996861525 |

| | | | |
|---|---|---|---|
| 1.5222968 | 0.054472511 | 0.956558709 | 0.996969084 |
| 1.071888377 | -0.054352495 | 0.956654327 | 0.997028756 |
| 0.825059414 | 0.054192444 | 0.956781841 | 0.997028756 |
| 2.733216464 | -0.054133163 | 0.956829071 | 0.997028756 |
| 1.619505516 | 0.054108925 | 0.956848382 | 0.997028756 |
| 0.317090322 | -0.05408002 | 0.956871411 | 0.997028756 |
| 0.543268781 | -0.054048839 | 0.956896253 | 0.997028756 |
| 0.662933978 | 0.054025091 | 0.956915173 | 0.997028756 |
| 3.230547934 | 0.054017121 | 0.956921523 | 0.997028756 |
| 0.127421246 | -0.054013403 | 0.956924486 | 0.997028756 |
| 1.227630841 | -0.053990194 | 0.956942977 | 0.997028756 |
| 0.233658648 | 0.053960815 | 0.956966384 | 0.997028756 |
| 0.477061818 | 0.053956125 | 0.95697012 | 0.997028756 |
| 0.157595413 | 0.053782429 | 0.957108509 | 0.997028756 |
| 1.18745381 | 0.053773699 | 0.957115464 | 0.997028756 |
| 2.710701582 | -0.053739822 | 0.957142455 | 0.997028756 |
| 1.076945051 | 0.053730551 | 0.957149842 | 0.997028756 |
| 0.149003769 | -0.053661458 | 0.957204891 | 0.997028756 |
| 1.613795827 | -0.053629675 | 0.957230213 | 0.997028756 |
| 2.692919327 | 0.05359158 | 0.957260565 | 0.997028756 |
| 0.134231813 | 0.053583085 | 0.957267333 | 0.997028756 |
| 0.351562052 | -0.053533434 | 0.957306892 | 0.997028756 |
| 0.25417818 | -0.053495695 | 0.95733696 | 0.997028756 |
| 0.394323499 | -0.05348093 | 0.957348724 | 0.997028756 |
| 2.677019926 | 0.053480565 | 0.957349015 | 0.997028756 |
| 0.492882252 | 0.053434804 | 0.957385475 | 0.997028756 |
| 1.486652289 | 0.053400824 | 0.957412549 | 0.997028756 |
| 2.006083368 | 0.053371402 | 0.957435991 | 0.997028756 |
| 0.182075664 | -0.05331277 | 0.957482706 | 0.997028756 |
| 0.112885581 | -0.053285131 | 0.957504727 | 0.997028756 |
| 0.206206426 | -0.053264367 | 0.957521271 | 0.997028756 |
| 2.702464757 | -0.053257869 | 0.957526448 | 0.997028756 |
| 2.178824328 | 0.053195308 | 0.957576294 | 0.997028756 |
| 1.170104885 | 0.053100339 | 0.957651961 | 0.997028756 |
| 1.118342045 | 0.053075904 | 0.95767143 | 0.997028756 |
| 1.334595022 | -0.053042764 | 0.957697835 | 0.997028756 |
| 0.465061816 | -0.05302993 | 0.957708061 | 0.997028756 |
| 0.377485318 | -0.052944507 | 0.957776123 | 0.997028756 |
| 0.364001384 | 0.052939281 | 0.957780287 | 0.997028756 |
| 3.237575922 | 0.052939147 | 0.957780393 | 0.997028756 |
| 1.489000944 | 0.052920335 | 0.957795382 | 0.997028756 |
| 1.489000944 | 0.052920335 | 0.957795382 | 0.997028756 |
| 1.095981504 | -0.052863969 | 0.957840293 | 0.997028756 |
| 2.721678545 | 0.052857931 | 0.957845104 | 0.997028756 |
| 3.236595256 | -0.052813409 | 0.957880577 | 0.997028756 |

| | | | |
|---|---|---|---|
| 2.751936891 | -0.052800704 | 0.957890701 | 0.997028756 |
| 0.345642158 | -0.052794212 | 0.957895873 | 0.997028756 |
| 0.397718301 | -0.052779435 | 0.957907648 | 0.997028756 |
| 3.237668495 | 0.052757045 | 0.957925487 | 0.997028756 |
| 0.172667258 | 0.052599722 | 0.958050838 | 0.997028756 |
| 2.714067577 | 0.05256302 | 0.958080082 | 0.997028756 |
| 1.05823226 | 0.052560953 | 0.958081729 | 0.997028756 |
| 0.272365338 | 0.05255298 | 0.958088082 | 0.997028756 |
| 0.195262023 | -0.052474956 | 0.95815025 | 0.997028756 |
| 0.110410297 | -0.052467528 | 0.958156169 | 0.997028756 |
| 0.178528426 | -0.052369395 | 0.95823436 | 0.997028756 |
| 3.236506206 | 0.05232128 | 0.958272698 | 0.997028756 |
| 0.722098789 | -0.052312748 | 0.958279496 | 0.997028756 |
| 0.173499012 | 0.052289234 | 0.958298232 | 0.997028756 |
| 2.741686277 | -0.052124297 | 0.958429653 | 0.997028756 |
| 1.654143801 | -0.052092931 | 0.958454646 | 0.997028756 |
| 0.195412853 | -0.051988041 | 0.958538222 | 0.997028756 |
| 2.752344633 | 0.051959942 | 0.958560612 | 0.997028756 |
| 1.263505349 | 0.051951997 | 0.958566942 | 0.997028756 |
| 0.522872753 | -0.051892977 | 0.95861397 | 0.997028756 |
| 0.073104878 | 0.051852385 | 0.958646315 | 0.997028756 |
| 0.2450057 | -0.051798999 | 0.958688853 | 0.997028756 |
| 0.154417614 | -0.051796984 | 0.958690458 | 0.997028756 |
| 1.200076656 | -0.051766271 | 0.958714932 | 0.997028756 |
| 0.310726346 | -0.051752824 | 0.958725646 | 0.997028756 |
| 0.182057495 | 0.051652114 | 0.958805894 | 0.997028756 |
| 0.215590148 | 0.05159556 | 0.958850957 | 0.997028756 |
| 1.563956606 | 0.051593985 | 0.958852212 | 0.997028756 |
| 0.284278904 | 0.05150042 | 0.958926767 | 0.997028756 |
| 0.591800328 | -0.051419932 | 0.958990902 | 0.997028756 |
| 0.811787667 | -0.051399891 | 0.959006872 | 0.997028756 |
| 2.616305952 | 0.051391016 | 0.959013944 | 0.997028756 |
| 1.071504523 | -0.051381868 | 0.959021233 | 0.997028756 |
| 1.252001177 | 0.051351232 | 0.959045645 | 0.997028756 |
| 1.804022216 | 0.051324846 | 0.95906667 | 0.997028756 |
| 2.087461365 | -0.051323062 | 0.959068091 | 0.997028756 |
| 0.911699422 | -0.051282377 | 0.959100511 | 0.997028756 |
| 1.114079674 | 0.051275576 | 0.95910593 | 0.997028756 |
| 2.727191394 | 0.051255836 | 0.959121659 | 0.997028756 |
| 0.787671631 | -0.051249838 | 0.959126439 | 0.997028756 |
| 0.510420058 | -0.051249286 | 0.959126878 | 0.997028756 |
| 0.334317434 | 0.051232052 | 0.959140612 | 0.997028756 |
| 2.117473773 | -0.051211125 | 0.959157287 | 0.997028756 |
| 0.291993898 | -0.05111032 | 0.959237612 | 0.997028756 |
| 2.662437131 | 0.051096686 | 0.959248477 | 0.997028756 |

| | | | |
|---|---|---|---|
| 0.192775974 | 0.051094755 | 0.959250015 | 0.997028756 |
| 3.23570764 | -0.051090821 | 0.95925315 | 0.997028756 |
| 0.26070827 | 0.051050073 | 0.95928562 | 0.997028756 |
| 2.098721619 | 0.05099165 | 0.959332174 | 0.997028756 |
| 1.098478925 | 0.050969957 | 0.95934946 | 0.997028756 |
| 1.162518365 | -0.050936203 | 0.959376357 | 0.997028756 |
| 0.440286489 | 0.050923506 | 0.959386475 | 0.997028756 |
| 1.1984639 | 0.050892548 | 0.959411144 | 0.997028756 |
| 0.345741205 | 0.050852674 | 0.959442917 | 0.997028756 |
| 2.669968682 | 0.050841534 | 0.959451795 | 0.997028756 |
| 0.829958852 | 0.050816976 | 0.959471363 | 0.997028756 |
| 0.589797238 | 0.050726767 | 0.959543247 | 0.997028756 |
| 2.705604087 | -0.05066199 | 0.959594866 | 0.997028756 |
| 1.657635036 | 0.050650083 | 0.959604354 | 0.997028756 |
| 1.625661803 | 0.050623998 | 0.95962514 | 0.997028756 |
| 3.234214397 | -0.05060637 | 0.959639187 | 0.997028756 |
| 0.656920677 | -0.050597609 | 0.959646168 | 0.997028756 |
| 1.547008565 | 0.050466121 | 0.959750946 | 0.997028756 |
| 0.431536077 | 0.050402771 | 0.959801428 | 0.997028756 |
| 0.353472731 | -0.050391062 | 0.959810759 | 0.997028756 |
| 0.306938102 | -0.050364263 | 0.959832114 | 0.997028756 |
| 0.109094675 | -0.050316278 | 0.959870352 | 0.997028756 |
| 1.134248211 | 0.050306638 | 0.959878034 | 0.997028756 |
| 0.111969272 | -0.05030364 | 0.959880423 | 0.997028756 |
| 0.422827617 | 0.05017737 | 0.959981045 | 0.997028756 |
| 0.181044243 | 0.05006668 | 0.960069252 | 0.997028756 |
| 0.140077628 | -0.050027629 | 0.960100371 | 0.997028756 |
| 0.332736856 | 0.049964449 | 0.960150718 | 0.997028756 |
| 0.466406577 | -0.049918431 | 0.96018739 | 0.997028756 |
| 0.177207346 | -0.0498729 | 0.960223673 | 0.997028756 |
| 0.368829091 | 0.049855789 | 0.960237308 | 0.997028756 |
| 0.140978764 | 0.049826636 | 0.960260541 | 0.997028756 |
| 3.229700263 | 0.049819865 | 0.960265936 | 0.997028756 |
| 0.416389791 | -0.04981469 | 0.96027006 | 0.997028756 |
| 0.392622174 | 0.049812739 | 0.960271615 | 0.997028756 |
| 0.324570032 | 0.049775515 | 0.960301279 | 0.997028756 |
| 0.405504724 | 0.049768378 | 0.960306966 | 0.997028756 |
| 0.068474761 | 0.049767323 | 0.960307807 | 0.997028756 |
| 0.533670984 | -0.049728477 | 0.960338763 | 0.997028756 |
| 2.058137489 | -0.049698023 | 0.960363032 | 0.997028756 |
| 0.135459634 | 0.049555438 | 0.960476658 | 0.997028756 |
| 2.773444663 | 0.049498422 | 0.960522094 | 0.997028756 |
| 0.693153584 | 0.049488433 | 0.960530055 | 0.997028756 |
| 0.240474226 | -0.049480383 | 0.96053647 | 0.997028756 |
| 0.124857581 | 0.049316162 | 0.96066734 | 0.997028756 |

| | | | |
| --- | --- | --- | --- |
| 0.175076096 | -0.049308293 | 0.96067361 | 0.997028756 |
| 0.27503777 | 0.049305715 | 0.960675666 | 0.997028756 |
| 0.247822442 | -0.049290984 | 0.960687405 | 0.997028756 |
| 0.438710701 | 0.049209555 | 0.960752297 | 0.997028756 |
| 0.242946397 | 0.049184571 | 0.960772207 | 0.997028756 |
| 0.76465848 | 0.049093423 | 0.960844845 | 0.997028756 |
| 2.66070665 | 0.049085392 | 0.960851245 | 0.997028756 |
| 2.080398807 | 0.049071547 | 0.960862279 | 0.997028756 |
| 0.259130539 | 0.048994763 | 0.960923469 | 0.997028756 |
| 0.11140188 | 0.048982603 | 0.96093316 | 0.997028756 |
| 0.178451826 | 0.048979662 | 0.960935504 | 0.997028756 |
| 0.274493851 | 0.048941164 | 0.960966184 | 0.997028756 |
| 0.222891149 | -0.048938025 | 0.960968686 | 0.997028756 |
| 0.124233988 | 0.048918048 | 0.960984606 | 0.997028756 |
| 0.661383768 | 0.048900045 | 0.960998953 | 0.997028756 |
| 0.6516282 | 0.048883923 | 0.961011801 | 0.997028756 |
| 2.762609288 | -0.048878769 | 0.961015908 | 0.997028756 |
| 0.486185041 | -0.048852752 | 0.961036642 | 0.997028756 |
| 0.41797701 | 0.048810378 | 0.961070412 | 0.997028756 |
| 0.515906234 | 0.048792249 | 0.961084859 | 0.997028756 |
| 1.023157908 | -0.048767391 | 0.96110467 | 0.997028756 |
| 3.234595976 | -0.048736363 | 0.961129397 | 0.997028756 |
| 0.11680261 | -0.048704781 | 0.961154566 | 0.997028756 |
| 0.282860989 | -0.048658299 | 0.961191609 | 0.997028756 |
| 0.208442157 | -0.048645765 | 0.961201598 | 0.997028756 |
| 1.661828828 | -0.048611633 | 0.961228799 | 0.997028756 |
| 2.087148234 | -0.04855478 | 0.961274108 | 0.997028756 |
| 2.75108771 | 0.048531526 | 0.96129264 | 0.997028756 |
| 2.758731941 | 0.048444289 | 0.961362163 | 0.997028756 |
| 3.229866936 | 0.048438043 | 0.961367141 | 0.997028756 |
| 3.238651676 | 0.048357857 | 0.961431045 | 0.997028756 |
| 0.249507218 | 0.048341568 | 0.961444026 | 0.997028756 |
| 1.093998225 | 0.048214113 | 0.961545603 | 0.997028756 |
| 0.133978033 | -0.048132988 | 0.961610256 | 0.997028756 |
| 0.995175844 | -0.048125205 | 0.961616459 | 0.997028756 |
| 1.625838882 | 0.048123687 | 0.961617669 | 0.997028756 |
| 0.30327073 | 0.048111553 | 0.961627339 | 0.997028756 |
| 0.529331949 | 0.048089954 | 0.961644552 | 0.997028756 |
| 1.652243483 | -0.04803499 | 0.961688357 | 0.997028756 |
| 0.230088457 | -0.048031343 | 0.961691263 | 0.997028756 |
| 2.281735286 | 0.048002073 | 0.96171459 | 0.997028756 |
| 0.27591835 | -0.047954041 | 0.96175287 | 0.997028756 |
| 0.403484477 | 0.04793075 | 0.961771432 | 0.997028756 |
| 0.635631036 | 0.047880966 | 0.961811109 | 0.997028756 |
| 2.155503336 | -0.047807142 | 0.961869944 | 0.997028756 |

| | | | |
|---|---|---|---|
| 1.252469635 | -0.047764019 | 0.961904313 | 0.997028756 |
| 0.35748171 | 0.047736072 | 0.961926585 | 0.997028756 |
| 2.062072084 | -0.047725072 | 0.961935353 | 0.997028756 |
| 1.150115005 | -0.04765807 | 0.961988752 | 0.997028756 |
| 3.23479494 | -0.04759047 | 0.962042628 | 0.997028756 |
| 2.169760969 | -0.047568438 | 0.962060186 | 0.997028756 |
| 0.385771525 | 0.047566194 | 0.962061975 | 0.997028756 |
| 0.385771525 | 0.047566194 | 0.962061975 | 0.997028756 |
| 0.385771525 | 0.047566194 | 0.962061975 | 0.997028756 |
| 0.385771525 | 0.047566194 | 0.962061975 | 0.997028756 |
| 1.740147592 | -0.047543025 | 0.96208044 | 0.997028756 |
| 2.156382128 | 0.0475187 | 0.962099827 | 0.997028756 |
| 2.117294654 | -0.047484414 | 0.962127152 | 0.997028756 |
| 0.815304835 | 0.047480851 | 0.962129991 | 0.997028756 |
| 0.239423892 | -0.047451679 | 0.962153242 | 0.997028756 |
| 0.09280948 | 0.047390946 | 0.962201645 | 0.997028756 |
| 0.151704362 | 0.04736794 | 0.962219981 | 0.997028756 |
| 1.569944909 | 0.047309092 | 0.962266882 | 0.997028756 |
| 0.359871893 | -0.047284659 | 0.962286355 | 0.997028756 |
| 0.168339492 | -0.047260257 | 0.962305803 | 0.997028756 |
| 0.353273809 | -0.047244355 | 0.962318476 | 0.997028756 |
| 2.750957285 | 0.047213724 | 0.96234289 | 0.997028756 |
| 2.154738622 | 0.047146428 | 0.962396524 | 0.997028756 |
| 0.752154035 | 0.047138388 | 0.962402932 | 0.997028756 |
| 0.795538996 | 0.047128177 | 0.96241107 | 0.997028756 |
| 0.131006059 | -0.047127438 | 0.962411659 | 0.997028756 |
| 0.271308549 | 0.047065933 | 0.962460679 | 0.997028756 |
| 0.589128416 | 0.047041091 | 0.962480478 | 0.997028756 |
| 0.774565777 | -0.046966771 | 0.962539711 | 0.997028756 |
| 2.688198189 | -0.046932358 | 0.962567139 | 0.997028756 |
| 0.130034911 | -0.046915893 | 0.962580261 | 0.997028756 |
| 0.417630603 | -0.046889229 | 0.962601513 | 0.997028756 |
| 1.173139802 | 0.046888159 | 0.962602366 | 0.997028756 |
| 0.844798787 | 0.046879299 | 0.962609427 | 0.997028756 |
| 0.406073851 | 0.046878222 | 0.962610285 | 0.997028756 |
| 0.8235273 | 0.046838319 | 0.962642088 | 0.997028756 |
| 2.088971843 | 0.046835902 | 0.962644015 | 0.997028756 |
| 0.467661892 | -0.046818184 | 0.962658136 | 0.997028756 |
| 0.55165705 | 0.04678636 | 0.9626835 | 0.997028756 |
| 0.282322993 | 0.046748422 | 0.962713738 | 0.997028756 |
| 0.482434631 | 0.046736092 | 0.962723564 | 0.997028756 |
| 0.283186594 | 0.046731141 | 0.96272751 | 0.997028756 |
| 2.693321759 | 0.046718308 | 0.962737739 | 0.997028756 |
| 0.294963762 | -0.046684919 | 0.96276435 | 0.997028756 |
| 0.231039904 | 0.046683609 | 0.962765395 | 0.997028756 |

| | | | |
|---|---|---|---|
| 0.159856831 | -0.046673302 | 0.962773609 | 0.997028756 |
| 0.229665461 | 0.046660477 | 0.962783831 | 0.997028756 |
| 1.176130395 | -0.0465751 | 0.962851878 | 0.997028756 |
| 0.079785798 | -0.046540775 | 0.962879235 | 0.997028756 |
| 0.101590162 | -0.046481316 | 0.962926625 | 0.997028756 |
| 1.62980205 | 0.046471759 | 0.962934243 | 0.997028756 |
| 0.524522253 | 0.046432693 | 0.962965379 | 0.997028756 |
| 0.35159674 | -0.046260459 | 0.963102655 | 0.997028756 |
| 2.601464784 | -0.046199509 | 0.963151234 | 0.997028756 |
| 0.440680518 | -0.04619752 | 0.963152819 | 0.997028756 |
| 0.393727184 | 0.046194686 | 0.963155078 | 0.997028756 |
| 2.126194579 | -0.046174599 | 0.963171088 | 0.997028756 |
| 1.200225915 | 0.046078044 | 0.963248046 | 0.997028756 |
| 0.591918756 | -0.046076139 | 0.963249564 | 0.997028756 |
| 1.609745339 | -0.046042189 | 0.963276623 | 0.997028756 |
| 3.233638861 | -0.046036408 | 0.963281232 | 0.997028756 |
| 0.582079825 | -0.046011121 | 0.963301386 | 0.997028756 |
| 2.115943608 | 0.045992455 | 0.963316264 | 0.997028756 |
| 2.199261362 | 0.045985567 | 0.963321753 | 0.997028756 |
| 1.232082261 | -0.045979844 | 0.963326315 | 0.997028756 |
| 0.481856329 | -0.045942959 | 0.963355714 | 0.997028756 |
| 0.141034229 | 0.045941013 | 0.963357265 | 0.997028756 |
| 2.685038384 | -0.045918752 | 0.963375008 | 0.997028756 |
| 2.678200716 | 0.045887501 | 0.963399917 | 0.997028756 |
| 0.347908251 | -0.045832801 | 0.963443515 | 0.997028756 |
| 3.235181871 | -0.04579199 | 0.963476043 | 0.997028756 |
| 3.233644091 | -0.045789113 | 0.963478336 | 0.997028756 |
| 2.746710468 | -0.045779375 | 0.963486098 | 0.997028756 |
| 0.380634897 | 0.045774054 | 0.963490339 | 0.997028756 |
| 3.228497049 | 0.045755465 | 0.963505156 | 0.997028756 |
| 0.182258297 | -0.045746991 | 0.963511909 | 0.997028756 |
| 0.531191099 | 0.045741761 | 0.963516078 | 0.997028756 |
| 0.411621637 | -0.045720497 | 0.963533027 | 0.997028756 |
| 0.573930126 | -0.045694558 | 0.963553701 | 0.997028756 |
| 0.206427026 | 0.045683422 | 0.963562577 | 0.997028756 |
| 1.551827564 | 0.045572804 | 0.963650746 | 0.997028756 |
| 2.730318563 | 0.045561032 | 0.963660129 | 0.997028756 |
| 0.33655887 | -0.045517285 | 0.963694998 | 0.997028756 |
| 1.046343816 | 0.045509096 | 0.963701525 | 0.997028756 |
| 2.690734297 | -0.045453193 | 0.963746083 | 0.997028756 |
| 0.72292723 | 0.045324063 | 0.963849008 | 0.997028756 |
| 0.528229846 | 0.04528353 | 0.963881315 | 0.997028756 |
| 0.599232923 | 0.04522497 | 0.963927992 | 0.997028756 |
| 0.681472018 | 0.045224401 | 0.963928445 | 0.997028756 |
| 0.405905858 | -0.045154569 | 0.963984106 | 0.997028756 |

| | | | |
|---|---|---|---|
| 1.256335706 | -0.045105285 | 0.964023389 | 0.997028756 |
| 3.238556713 | 0.045086285 | 0.964038533 | 0.997028756 |
| 0.334417005 | 0.045074254 | 0.964048123 | 0.997028756 |
| 0.364165334 | -0.045067589 | 0.964053435 | 0.997028756 |
| 0.71963973 | -0.045002278 | 0.964105493 | 0.997028756 |
| 0.388209095 | 0.044999816 | 0.964107456 | 0.997028756 |
| 0.464356303 | -0.044968415 | 0.964132485 | 0.997028756 |
| 1.361605103 | -0.044965201 | 0.964135047 | 0.997028756 |
| 0.473898366 | -0.044962612 | 0.96413711 | 0.997028756 |
| 1.072111919 | -0.044959829 | 0.964139329 | 0.997028756 |
| 1.689448243 | 0.044954643 | 0.964143462 | 0.997028756 |
| 0.457314539 | 0.04494256 | 0.964153093 | 0.997028756 |
| 1.138766527 | 0.044901489 | 0.96418583 | 0.997028756 |
| 3.235552395 | -0.044887696 | 0.964196824 | 0.997028756 |
| 2.71568155 | -0.044877066 | 0.964205297 | 0.997028756 |
| 0.205491616 | 0.04487374 | 0.964207948 | 0.997028756 |
| 1.093985571 | -0.04486766 | 0.964212794 | 0.997028756 |
| 0.348985072 | -0.04484808 | 0.964228401 | 0.997028756 |
| 1.217087576 | 0.044840366 | 0.96423455 | 0.997028756 |
| 2.706441263 | 0.044808785 | 0.964259723 | 0.997028756 |
| 0.372845958 | 0.044808782 | 0.964259725 | 0.997028756 |
| 0.241422133 | 0.044718238 | 0.964331896 | 0.997028756 |
| 3.23666893 | 0.04468195 | 0.964360821 | 0.997028756 |
| 0.649019447 | 0.044657634 | 0.964380204 | 0.997028756 |
| 0.455249683 | 0.044618922 | 0.96441106 | 0.997028756 |
| 1.242941632 | 0.044608861 | 0.964419079 | 0.997028756 |
| 0.958573081 | 0.044599455 | 0.964426577 | 0.997028756 |
| 1.692668041 | 0.044588083 | 0.964435642 | 0.997028756 |
| 3.234814587 | -0.044511345 | 0.964496809 | 0.997028756 |
| 0.661907674 | -0.044498055 | 0.964507402 | 0.997028756 |
| 0.574745207 | 0.044483624 | 0.964518905 | 0.997028756 |
| 1.262081999 | 0.044444849 | 0.964549813 | 0.997028756 |
| 0.279996637 | -0.044412199 | 0.964575838 | 0.997028756 |
| 0.667102948 | 0.044371049 | 0.964608639 | 0.997028756 |
| 0.137896721 | -0.044366701 | 0.964612104 | 0.997028756 |
| 2.161361335 | -0.04435346 | 0.964622659 | 0.997028756 |
| 2.110272875 | -0.044337471 | 0.964635403 | 0.997028756 |
| 2.68623766 | 0.044309218 | 0.964657924 | 0.997028756 |
| 1.402788073 | 0.044284879 | 0.964677324 | 0.997028756 |
| 1.168113808 | -0.044270955 | 0.964688424 | 0.997028756 |
| 0.442160109 | -0.044244833 | 0.964709246 | 0.997028756 |
| 0.413001442 | -0.04420375 | 0.964741993 | 0.997028756 |
| 1.61566455 | 0.044146445 | 0.964787671 | 0.997028756 |
| 1.181087221 | -0.044118562 | 0.964809897 | 0.997028756 |
| 0.562676983 | -0.044115621 | 0.964812241 | 0.997028756 |

| | | | |
|---|---|---|---|
| 0.774864894 | 0.044044651 | 0.964868812 | 0.997028756 |
| 1.162530646 | -0.044006894 | 0.964898909 | 0.997028756 |
| 2.091073746 | 0.043986776 | 0.964914945 | 0.997028756 |
| 1.655989501 | 0.043961246 | 0.964935295 | 0.997028756 |
| 0.279389816 | 0.043958908 | 0.964937159 | 0.997028756 |
| 0.495978288 | 0.043928234 | 0.964961609 | 0.997028756 |
| 0.361292165 | 0.043872599 | 0.965005957 | 0.997028756 |
| 2.115884382 | -0.043846028 | 0.965027137 | 0.997028756 |
| 0.073616774 | -0.043842346 | 0.965030072 | 0.997028756 |
| 0.545311735 | -0.04383979 | 0.96503211 | 0.997028756 |
| 0.404335607 | -0.043804365 | 0.965060348 | 0.997028756 |
| 0.392296859 | -0.04377815 | 0.965081244 | 0.997028756 |
| 0.060264301 | 0.043768677 | 0.965088795 | 0.997028756 |
| 0.141520167 | -0.043738842 | 0.965112577 | 0.997028756 |
| 1.625688738 | 0.043694075 | 0.965148262 | 0.997028756 |
| 1.625688738 | 0.043694075 | 0.965148262 | 0.997028756 |
| 1.625688738 | 0.043694075 | 0.965148262 | 0.997028756 |
| 3.230240338 | -0.043658082 | 0.965176953 | 0.997028756 |
| 3.23728719 | 0.043648889 | 0.965184281 | 0.997028756 |
| 1.620648841 | 0.043584629 | 0.965235504 | 0.997028756 |
| 2.725526242 | -0.043514828 | 0.965291145 | 0.997028756 |
| 0.278714696 | 0.043496676 | 0.965305615 | 0.997028756 |
| 2.684201714 | -0.043495976 | 0.965306172 | 0.997028756 |
| 0.665552711 | 0.043494001 | 0.965307746 | 0.997028756 |
| 1.10574347 | -0.043482578 | 0.965316852 | 0.997028756 |
| 1.16230014 | -0.043434137 | 0.965355466 | 0.997028756 |
| 2.12976334 | -0.043406104 | 0.965377812 | 0.997028756 |
| 0.099660939 | 0.043347385 | 0.965424619 | 0.997028756 |
| 0.5754286 | 0.04333999 | 0.965430514 | 0.997028756 |
| 1.637888142 | 0.043281991 | 0.965476747 | 0.997028756 |
| 0.204625161 | 0.043263113 | 0.965491795 | 0.997028756 |
| 0.322262011 | -0.043225224 | 0.965521998 | 0.997028756 |
| 1.149523583 | 0.043210514 | 0.965533724 | 0.997028756 |
| 0.454099066 | -0.043205883 | 0.965537416 | 0.997028756 |
| 1.620681324 | 0.043202088 | 0.96554044 | 0.997028756 |
| 0.778034085 | -0.043110148 | 0.96561373 | 0.997028756 |
| 0.3482433 | 0.043079094 | 0.965638485 | 0.997028756 |
| 3.231596591 | 0.043061027 | 0.965652886 | 0.997028756 |
| 0.37008753 | -0.043011067 | 0.965692712 | 0.997028756 |
| 2.285923795 | -0.042995681 | 0.965704977 | 0.997028756 |
| 0.2205989 | -0.042981742 | 0.965716089 | 0.997028756 |
| 3.231906411 | -0.042944204 | 0.965746012 | 0.997028756 |
| 0.156671957 | -0.042927478 | 0.965759344 | 0.997028756 |
| 3.227634976 | -0.042922425 | 0.965763373 | 0.997028756 |
| 3.230743079 | -0.04291606 | 0.965768447 | 0.997028756 |

| | | | |
|---|---|---|---|
| 0.225270165 | -0.042906569 | 0.965776013 | 0.997028756 |
| 0.510590474 | 0.042893906 | 0.965786107 | 0.997028756 |
| 1.175948271 | 0.042864699 | 0.965809389 | 0.997028756 |
| 0.32913781 | -0.042813684 | 0.965850055 | 0.997028756 |
| 0.224307521 | -0.042813258 | 0.965850396 | 0.997028756 |
| 2.099427214 | -0.042777008 | 0.965879292 | 0.997028756 |
| 0.177316663 | -0.04274026 | 0.965908586 | 0.997028756 |
| 2.706852964 | -0.042693722 | 0.965945684 | 0.997028756 |
| 0.187025394 | 0.042692521 | 0.965946641 | 0.997028756 |
| 0.151275627 | -0.042660097 | 0.965972489 | 0.997028756 |
| 0.235844692 | 0.04265478 | 0.965976727 | 0.997028756 |
| 0.188222641 | -0.042622654 | 0.966002337 | 0.997028756 |
| 0.307728736 | 0.042616539 | 0.966007211 | 0.997028756 |
| 0.392643955 | 0.042614797 | 0.9660086 | 0.997028756 |
| 2.678796994 | -0.042586061 | 0.966031507 | 0.997028756 |
| 3.235346509 | 0.042502753 | 0.966097917 | 0.997028756 |
| 2.710173908 | -0.042488251 | 0.966109477 | 0.997028756 |
| 2.684768344 | -0.042488065 | 0.966109626 | 0.997028756 |
| 0.30034046 | 0.042482926 | 0.966113723 | 0.997028756 |
| 0.096435488 | -0.042466919 | 0.966126483 | 0.997028756 |
| 2.803905357 | 0.042450209 | 0.966139804 | 0.997028756 |
| 0.107997715 | -0.0424182 | 0.96616532 | 0.997028756 |
| 2.857316045 | -0.042368186 | 0.966205189 | 0.997028756 |
| 0.57457735 | -0.042331349 | 0.966234554 | 0.997028756 |
| 3.231781122 | -0.042330124 | 0.966235532 | 0.997028756 |
| 0.207371191 | -0.042328807 | 0.966236581 | 0.997028756 |
| 1.219878862 | -0.042306225 | 0.966254583 | 0.997028756 |
| 0.139568096 | -0.042270227 | 0.966283279 | 0.997028756 |
| 0.483912221 | 0.042228848 | 0.966316266 | 0.997028756 |
| 0.666552362 | -0.042225851 | 0.966318655 | 0.997028756 |
| 0.99860438 | 0.042222734 | 0.96632114 | 0.997028756 |
| 0.321879756 | 0.042213583 | 0.966328435 | 0.997028756 |
| 2.635655933 | 0.042173443 | 0.966360433 | 0.997028756 |
| 0.450819251 | 0.042140463 | 0.966386724 | 0.997028756 |
| 3.234690755 | 0.04211817 | 0.966404496 | 0.997028756 |
| 0.355933544 | -0.042079142 | 0.966435608 | 0.997028756 |
| 0.561888127 | -0.042066255 | 0.966445881 | 0.997028756 |
| 2.116656955 | -0.042057933 | 0.966452515 | 0.997028756 |
| 0.206480708 | -0.042038737 | 0.966467818 | 0.997028756 |
| 0.511187907 | -0.04197011 | 0.966522526 | 0.997028756 |
| 0.511187907 | -0.04197011 | 0.966522526 | 0.997028756 |
| 0.143315713 | -0.041965794 | 0.966525967 | 0.997028756 |
| 0.48471291 | 0.041954607 | 0.966534885 | 0.997028756 |
| 1.169086915 | 0.041879285 | 0.96659493 | 0.997028756 |
| 0.267499714 | 0.041849355 | 0.96661879 | 0.997028756 |

| | | | |
|---|---|---|---|
| 0.089870645 | 0.041845827 | 0.966621602 | 0.997028756 |
| 0.14551421 | -0.041834949 | 0.966630274 | 0.997028756 |
| 0.8040966 | -0.041811635 | 0.96664886 | 0.997028756 |
| 1.213583869 | 0.041788218 | 0.966667528 | 0.997028756 |
| 3.228971204 | -0.041787778 | 0.966667878 | 0.997028756 |
| 2.107141031 | 0.041784971 | 0.966670116 | 0.997028756 |
| 0.455911402 | 0.041694698 | 0.96674208 | 0.997036318 |
| 0.738916848 | 0.041681757 | 0.966752397 | 0.997036318 |
| 2.678864889 | 0.041651432 | 0.966776572 | 0.997036318 |
| 0.248448964 | 0.041591848 | 0.966824072 | 0.997036318 |
| 2.775388025 | 0.041582775 | 0.966831305 | 0.997036318 |
| 1.167132396 | 0.041560491 | 0.96684907 | 0.997036318 |
| 1.170225554 | 0.041532476 | 0.966871403 | 0.997036318 |
| 0.106138349 | -0.041529685 | 0.966873628 | 0.997036318 |
| 3.228663317 | -0.041494306 | 0.966901832 | 0.997040115 |
| 0.235304366 | -0.041390756 | 0.966984382 | 0.997099646 |
| 0.521277468 | -0.041360362 | 0.967008612 | 0.997099646 |
| 0.4792022 | -0.041207046 | 0.967130837 | 0.997166902 |
| 1.406198804 | -0.041166107 | 0.967163473 | 0.997166902 |
| 1.115655949 | -0.04107799 | 0.967233721 | 0.997166902 |
| 0.304189131 | -0.041075255 | 0.967235902 | 0.997166902 |
| 0.192711257 | -0.041071868 | 0.967238602 | 0.997166902 |
| 0.213623839 | -0.041065351 | 0.967243797 | 0.997166902 |
| 1.563260168 | 0.041053917 | 0.967252913 | 0.997166902 |
| 0.821385792 | -0.04100959 | 0.96728825 | 0.997166902 |
| 0.28494113 | 0.040886233 | 0.967386593 | 0.997166902 |
| 2.654872718 | -0.040873433 | 0.967396797 | 0.997166902 |
| 0.73480397 | 0.040851149 | 0.967414562 | 0.997166902 |
| 0.39911513 | -0.04084767 | 0.967417336 | 0.997166902 |
| 0.36907545 | -0.04082472 | 0.967435632 | 0.997166902 |
| 0.206320054 | -0.040702192 | 0.967533314 | 0.997166902 |
| 2.250174629 | -0.040679845 | 0.967551129 | 0.997166902 |
| 2.107748159 | 0.040659597 | 0.967567272 | 0.997166902 |
| 0.748465921 | -0.040546033 | 0.967657808 | 0.997166902 |
| 2.778879133 | 0.040487244 | 0.967704677 | 0.997166902 |
| 0.312642486 | 0.040486817 | 0.967705017 | 0.997166902 |
| 1.156373562 | 0.04045255 | 0.967732336 | 0.997166902 |
| 3.22995126 | -0.040450655 | 0.967733847 | 0.997166902 |
| 2.113614283 | 0.0404037 | 0.96777128 | 0.997166902 |
| 0.50644907 | -0.040369553 | 0.967798504 | 0.997166902 |
| 0.308271934 | -0.040352058 | 0.967812451 | 0.997166902 |
| 1.637650292 | -0.040348956 | 0.967814924 | 0.997166902 |
| 1.128968913 | -0.040339306 | 0.967822618 | 0.997166902 |
| 2.664408564 | 0.040336465 | 0.967824883 | 0.997166902 |
| 0.620463774 | 0.040331888 | 0.967828531 | 0.997166902 |

| | | | |
|---|---|---|---|
| 0.781143101 | -0.040277737 | 0.967871703 | 0.997166902 |
| 2.086608042 | 0.040275593 | 0.967873412 | 0.997166902 |
| 1.677600526 | 0.040252197 | 0.967892064 | 0.997166902 |
| 1.234979783 | 0.040173923 | 0.967954467 | 0.997166902 |
| 0.25346492 | -0.040150682 | 0.967972996 | 0.997166902 |
| 0.182798652 | -0.040062752 | 0.968043098 | 0.997166902 |
| 3.231187589 | -0.039953841 | 0.968129926 | 0.997166902 |
| 0.134687208 | 0.039917239 | 0.968159107 | 0.997166902 |
| 2.752856486 | 0.039886032 | 0.968183987 | 0.997166902 |
| 1.580784976 | 0.039756642 | 0.968287143 | 0.997166902 |
| 1.580784976 | 0.039756642 | 0.968287143 | 0.997166902 |
| 0.24002651 | -0.039732756 | 0.968306186 | 0.997166902 |
| 0.200226571 | -0.039731613 | 0.968307098 | 0.997166902 |
| 0.337583781 | 0.039716412 | 0.968319217 | 0.997166902 |
| 1.686439435 | -0.03970945 | 0.968324768 | 0.997166902 |
| 2.140040505 | 0.039653718 | 0.9683692 | 0.997166902 |
| 2.17922675 | 0.039629595 | 0.968388432 | 0.997166902 |
| 0.418631127 | 0.039626914 | 0.96839057 | 0.997166902 |
| 1.232804744 | 0.039609159 | 0.968404726 | 0.997166902 |
| 0.305987691 | -0.039569398 | 0.968436425 | 0.997166902 |
| 0.292036026 | 0.039528839 | 0.968468761 | 0.997166902 |
| 0.183783457 | -0.039508115 | 0.968485284 | 0.997166902 |
| 3.230689922 | 0.039470292 | 0.968515438 | 0.997166902 |
| 0.700532349 | 0.039460515 | 0.968523234 | 0.997166902 |
| 1.132887002 | 0.039451035 | 0.968530792 | 0.997166902 |
| 1.165448333 | -0.039447098 | 0.968533931 | 0.997166902 |
| 3.235282695 | -0.03942253 | 0.968553518 | 0.997166902 |
| 0.124014526 | 0.03941602 | 0.968558708 | 0.997166902 |
| 0.192096037 | 0.039390867 | 0.968578761 | 0.997166902 |
| 1.648209678 | -0.039358844 | 0.968604292 | 0.997166902 |
| 0.420528271 | 0.039355518 | 0.968606944 | 0.997166902 |
| 0.265164418 | -0.039340411 | 0.968618988 | 0.997166902 |
| 0.102917882 | -0.039310952 | 0.968642475 | 0.997166902 |
| 1.071751023 | -0.03923559 | 0.968702559 | 0.997166902 |
| 1.113949002 | 0.039230421 | 0.96870668 | 0.997166902 |
| 0.534120103 | -0.039226837 | 0.968709537 | 0.997166902 |
| 0.166038154 | 0.03921666 | 0.968717651 | 0.997166902 |
| 0.619223511 | 0.039201564 | 0.968729687 | 0.997166902 |
| 0.536668635 | 0.039179897 | 0.968746961 | 0.997166902 |
| 2.669419445 | -0.03916852 | 0.968756032 | 0.997166902 |
| 2.139282678 | 0.039145599 | 0.968774306 | 0.997166902 |
| 0.212222558 | 0.039125113 | 0.968790639 | 0.997166902 |
| 2.701963967 | -0.03902789 | 0.968868152 | 0.997171332 |
| 1.68147716 | -0.039012132 | 0.968880716 | 0.997171332 |
| 2.123636246 | -0.039002493 | 0.968888401 | 0.997171332 |

| | | | |
|---|---|---|---|
| 2.115446544 | 0.038996666 | 0.968893047 | 0.997171332 |
| 2.139456387 | 0.038947917 | 0.968931913 | 0.997177608 |
| 3.232589001 | -0.038917129 | 0.96895646 | 0.997177608 |
| 0.15175745 | 0.038896732 | 0.968972722 | 0.997177608 |
| 0.246054735 | -0.038830758 | 0.969025322 | 0.997206498 |
| 1.774672958 | 0.03872928 | 0.969106229 | 0.997264516 |
| 0.554953234 | 0.038696986 | 0.969131977 | 0.997265079 |
| 0.157911702 | -0.038656765 | 0.969164044 | 0.997265079 |
| 0.124540364 | -0.038610875 | 0.969200632 | 0.997265079 |
| 1.150612403 | 0.038605537 | 0.969204888 | 0.997265079 |
| 0.195011612 | 0.038468411 | 0.969314217 | 0.997296415 |
| 3.234753979 | -0.038443792 | 0.969333845 | 0.997296415 |
| 0.260194634 | -0.038425991 | 0.969348038 | 0.997296415 |
| 0.191694279 | -0.038405566 | 0.969364323 | 0.997296415 |
| 0.251378842 | -0.038388495 | 0.969377934 | 0.997296415 |
| 0.458707632 | 0.038382749 | 0.969382516 | 0.997296415 |
| 3.228566753 | -0.038254699 | 0.969484609 | 0.997375075 |
| 3.230115609 | -0.038150708 | 0.969567521 | 0.997375075 |
| 0.414611195 | -0.038150465 | 0.969567716 | 0.997375075 |
| 0.527828783 | 0.038118563 | 0.969593151 | 0.997375075 |
| 1.146376525 | 0.038108102 | 0.969601491 | 0.997375075 |
| 3.236464054 | -0.038086872 | 0.969618418 | 0.997375075 |
| 0.201225277 | 0.038071481 | 0.96963069 | 0.997375075 |
| 3.228867787 | -0.03798264 | 0.969701523 | 0.997422701 |
| 0.607577172 | -0.037876166 | 0.969786416 | 0.997455405 |
| 0.528589968 | 0.037867757 | 0.969793121 | 0.997455405 |
| 0.242689447 | 0.037850454 | 0.969806917 | 0.997455405 |
| 1.128934656 | 0.037764717 | 0.969875276 | 0.997471774 |
| 2.691721202 | -0.037763095 | 0.969876569 | 0.997471774 |
| 0.67531958 | 0.037738184 | 0.969896431 | 0.997471774 |
| 1.596416815 | -0.037704254 | 0.969923484 | 0.997474365 |
| 0.673563383 | -0.037672347 | 0.969948924 | 0.997475298 |
| 0.330700576 | -0.03758831 | 0.970015929 | 0.997499778 |
| 1.395631428 | -0.037559066 | 0.970039245 | 0.997499778 |
| 0.633658244 | 0.037546471 | 0.970049288 | 0.997499778 |
| 0.597869189 | 0.037438765 | 0.970135164 | 0.997499778 |
| 1.644393947 | 0.037432607 | 0.970140074 | 0.997499778 |
| 2.705771434 | -0.037372077 | 0.970188337 | 0.997499778 |
| 0.16930735 | 0.037335871 | 0.970217205 | 0.997499778 |
| 0.501587641 | 0.037298283 | 0.970247174 | 0.997499778 |
| 1.573210464 | 0.037256706 | 0.970280325 | 0.997499778 |
| 1.573423429 | -0.037248646 | 0.970286752 | 0.997499778 |
| 0.261333306 | -0.037247164 | 0.970287933 | 0.997499778 |
| 0.183362745 | -0.037238782 | 0.970294617 | 0.997499778 |
| 0.271358276 | -0.037196182 | 0.970328583 | 0.997499778 |

| | | | |
|---|---|---|---|
| 0.615314583 | 0.037193928 | 0.97033038 | 0.997499778 |
| 1.601201109 | 0.037114123 | 0.970394011 | 0.997499778 |
| 1.601201109 | 0.037114123 | 0.970394011 | 0.997499778 |
| 1.601201109 | 0.037114123 | 0.970394011 | 0.997499778 |
| 0.641936339 | 0.037043434 | 0.970450374 | 0.997499778 |
| 3.229604023 | 0.037022671 | 0.970466929 | 0.997499778 |
| 1.546962284 | -0.036986378 | 0.970495867 | 0.997499778 |
| 0.699444424 | -0.036979012 | 0.97050174 | 0.997499778 |
| 0.231588495 | 0.036965549 | 0.970512475 | 0.997499778 |
| 0.840851851 | -0.036876598 | 0.970583399 | 0.997547457 |
| 2.705430791 | -0.036806513 | 0.970639281 | 0.997579674 |
| 2.10040327 | -0.036765511 | 0.970671974 | 0.997588056 |
| 0.341053369 | 0.036664001 | 0.970752912 | 0.997645685 |
| 0.294660349 | 0.036609366 | 0.970796476 | 0.997645685 |
| 0.670003673 | 0.036552649 | 0.970841699 | 0.997645685 |
| 1.625471338 | -0.036538862 | 0.970852692 | 0.997645685 |
| 2.137835736 | 0.036528721 | 0.970860778 | 0.997645685 |
| 0.102004654 | -0.036464286 | 0.970912155 | 0.997645685 |
| 3.233283866 | -0.036463671 | 0.970912646 | 0.997645685 |
| 2.166417706 | -0.036389711 | 0.970971618 | 0.997645685 |
| 0.738768873 | 0.036310113 | 0.971035086 | 0.997645685 |
| 2.713256264 | -0.036307662 | 0.971037041 | 0.997645685 |
| 0.188202481 | -0.036283742 | 0.971056113 | 0.997645685 |
| 2.136051756 | -0.036260871 | 0.97107435 | 0.997645685 |
| 1.195148845 | 0.036154893 | 0.971158853 | 0.997645685 |
| 3.228863918 | -0.036115342 | 0.971190389 | 0.997645685 |
| 0.424548396 | 0.036093797 | 0.971207569 | 0.997645685 |
| 1.668881797 | 0.036065908 | 0.971229806 | 0.997645685 |
| 0.472189754 | 0.036037192 | 0.971252703 | 0.997645685 |
| 0.198473631 | -0.036020736 | 0.971265825 | 0.997645685 |
| 0.138714949 | -0.036004361 | 0.971278882 | 0.997645685 |
| 0.120064548 | 0.035998959 | 0.971283189 | 0.997645685 |
| 1.109105717 | 0.035972118 | 0.971304591 | 0.997645685 |
| 1.076630854 | 0.035968083 | 0.971307809 | 0.997645685 |
| 1.952589076 | -0.035966276 | 0.97130925 | 0.997645685 |
| 0.525717692 | 0.035956622 | 0.971316947 | 0.997645685 |
| 0.590543487 | 0.035888315 | 0.971371413 | 0.997674015 |
| 1.156525566 | 0.035791169 | 0.971448874 | 0.997674015 |
| 1.614280886 | -0.03577221 | 0.971463992 | 0.997674015 |
| 2.0628724 | -0.03571375 | 0.971510606 | 0.997674015 |
| 2.709489945 | -0.035651988 | 0.971559855 | 0.997674015 |
| 1.535687085 | 0.035651791 | 0.971560011 | 0.997674015 |
| 1.314923696 | -0.035619942 | 0.971585407 | 0.997674015 |
| 1.191704455 | -0.03558592 | 0.971612535 | 0.997674015 |
| 1.1624337 | -0.035525346 | 0.971660836 | 0.997674015 |

| | | | |
|---|---|---|---|
| 1.685088829 | 0.035498852 | 0.971681961 | 0.997674015 |
| 2.105168148 | -0.035494219 | 0.971685656 | 0.997674015 |
| 0.80237244 | 0.035478478 | 0.971698208 | 0.997674015 |
| 0.107056372 | -0.035423857 | 0.971741762 | 0.997674015 |
| 3.233916393 | -0.035416399 | 0.971747708 | 0.997674015 |
| 2.18611786 | 0.035372086 | 0.971783043 | 0.997674015 |
| 3.234316296 | 0.035365357 | 0.971788408 | 0.997674015 |
| 3.229534545 | -0.035308409 | 0.971833818 | 0.997674015 |
| 2.687683861 | -0.035281766 | 0.971855063 | 0.997674015 |
| 1.646553964 | 0.035274944 | 0.971860503 | 0.997674015 |
| 1.632275425 | -0.035261188 | 0.971871471 | 0.997674015 |
| 1.32415678 | 0.035243639 | 0.971885465 | 0.997674015 |
| 0.573215867 | -0.035233722 | 0.971893373 | 0.997674015 |
| 1.135728716 | 0.035186285 | 0.971931199 | 0.997674015 |
| 0.576522235 | -0.035159017 | 0.971952942 | 0.997674015 |
| 0.45438461 | -0.035152693 | 0.971957985 | 0.997674015 |
| 0.201572951 | -0.035080057 | 0.972015904 | 0.997705213 |
| 0.357940819 | -0.035026038 | 0.972058979 | 0.997705213 |
| 0.440118048 | 0.034996997 | 0.972082135 | 0.997705213 |
| 0.65661198 | -0.034971937 | 0.972102119 | 0.997705213 |
| 0.392214565 | 0.034960707 | 0.972111073 | 0.997705213 |
| 0.836901208 | 0.034925145 | 0.97213943 | 0.997709131 |
| 2.093330528 | 0.034880805 | 0.972174787 | 0.997714467 |
| 0.749639013 | -0.034831862 | 0.972213814 | 0.997714467 |
| 0.459192252 | 0.034807848 | 0.972232963 | 0.997714467 |
| 2.049070185 | 0.03479553 | 0.972242785 | 0.997714467 |
| 2.239787449 | 0.034721823 | 0.972301559 | 0.997745431 |
| 2.164550339 | 0.03469614 | 0.972322039 | 0.997745431 |
| 2.695296522 | 0.0345881 | 0.972408191 | 0.997796979 |
| 3.229653878 | 0.034517563 | 0.972464437 | 0.997796979 |
| 0.213412384 | -0.034516253 | 0.972465482 | 0.997796979 |
| 0.569038634 | -0.034346089 | 0.972601173 | 0.997796979 |
| 0.077484973 | -0.034333011 | 0.972611601 | 0.997796979 |
| 0.108607216 | -0.034290408 | 0.972645574 | 0.997796979 |
| 1.109212707 | -0.034224651 | 0.972698009 | 0.997796979 |
| 0.252594884 | -0.034219192 | 0.972702362 | 0.997796979 |
| 3.234016711 | 0.034162712 | 0.972747401 | 0.997796979 |
| 0.414929073 | -0.034123031 | 0.972779043 | 0.997796979 |
| 0.431033301 | 0.034075177 | 0.972817203 | 0.997796979 |
| 2.108964602 | -0.034048655 | 0.972838352 | 0.997796979 |
| 1.129995975 | -0.03403896 | 0.972846083 | 0.997796979 |
| 1.614095455 | -0.034032667 | 0.972851102 | 0.997796979 |
| 1.614095455 | -0.034032667 | 0.972851102 | 0.997796979 |
| 0.253690385 | 0.034016947 | 0.972863637 | 0.997796979 |
| 2.947554261 | 0.033973018 | 0.972898667 | 0.997796979 |

| | | | |
|---|---|---|---|
| 2.741466815 | -0.03395438 | 0.972913529 | 0.997796979 |
| 0.679859604 | -0.033939406 | 0.97292547 | 0.997796979 |
| 0.329490291 | -0.033935968 | 0.972928212 | 0.997796979 |
| 1.604992753 | 0.033913613 | 0.972946038 | 0.997796979 |
| 0.433558844 | -0.033901144 | 0.972955981 | 0.997796979 |
| 0.786607805 | 0.033884636 | 0.972969145 | 0.997796979 |
| 0.184173675 | -0.033884444 | 0.972969298 | 0.997796979 |
| 1.271494705 | -0.033839336 | 0.973005268 | 0.997796979 |
| 0.109284308 | 0.033820784 | 0.973020062 | 0.997796979 |
| 0.441028122 | 0.033802194 | 0.973034887 | 0.997796979 |
| 0.293168851 | -0.033730533 | 0.973092031 | 0.997830411 |
| 0.175670671 | -0.033681478 | 0.973131149 | 0.997834346 |
| 0.328756504 | -0.033664168 | 0.973144952 | 0.997834346 |
| 0.479551498 | 0.033540664 | 0.973243438 | 0.99790347 |
| 0.837738037 | -0.033518072 | 0.973261454 | 0.99790347 |
| 0.671744098 | 0.033416428 | 0.973342509 | 0.997909853 |
| 2.086122934 | -0.033393067 | 0.973361138 | 0.997909853 |
| 0.489626623 | -0.033390324 | 0.973363326 | 0.997909853 |
| 0.254046538 | -0.033381126 | 0.973370661 | 0.997909853 |
| 1.112262072 | 0.03331218 | 0.973425641 | 0.997909853 |
| 2.137732309 | -0.033310986 | 0.973426593 | 0.997909853 |
| 0.247436752 | 0.033294817 | 0.973439487 | 0.997909853 |
| 1.803012284 | -0.033258427 | 0.973468506 | 0.997912394 |
| 1.196308026 | -0.033214267 | 0.973503721 | 0.997912394 |
| 0.404791483 | -0.033176395 | 0.973533922 | 0.997912394 |
| 0.631490667 | 0.033148568 | 0.973556112 | 0.997912394 |
| 0.235351738 | -0.03312589 | 0.973574197 | 0.997912394 |
| 0.54501574 | 0.033058819 | 0.973627682 | 0.997912394 |
| 3.231363073 | 0.033043219 | 0.973640123 | 0.997912394 |
| 0.508422443 | 0.033030311 | 0.973650416 | 0.997912394 |
| 2.707400239 | 0.033014704 | 0.973662862 | 0.997912394 |
| 0.669398039 | 0.032908378 | 0.973747652 | 0.997915577 |
| 0.316300607 | -0.032890447 | 0.973761951 | 0.997915577 |
| 2.225447202 | 0.032849706 | 0.97379444 | 0.997915577 |
| 0.287691881 | 0.032829558 | 0.973810507 | 0.997915577 |
| 2.132374257 | -0.03280954 | 0.973826471 | 0.997915577 |
| 2.744607189 | -0.032760402 | 0.973865656 | 0.997915577 |
| 0.60080665 | 0.032756952 | 0.973868407 | 0.997915577 |
| 0.371788183 | 0.032732937 | 0.973887558 | 0.997915577 |
| 1.083608556 | -0.032714738 | 0.973902071 | 0.997915577 |
| 0.300481882 | -0.032696724 | 0.973916436 | 0.997915577 |
| 0.137643306 | -0.03264168 | 0.973960331 | 0.997915577 |
| 0.375590454 | -0.032592053 | 0.973999907 | 0.997915577 |
| 1.107452614 | -0.032522766 | 0.974055161 | 0.997915577 |
| 0.653192182 | -0.032521998 | 0.974055773 | 0.997915577 |

| | | | |
|---|---|---|---|
| 1.590199469 | -0.032509888 | 0.974065431 | 0.997915577 |
| 0.232931208 | 0.032455609 | 0.974108717 | 0.997915577 |
| 1.163483293 | -0.032416436 | 0.974139955 | 0.997915577 |
| 0.46368001 | 0.032412327 | 0.974143232 | 0.997915577 |
| 2.147025688 | -0.03234379 | 0.974197888 | 0.997915577 |
| 1.141592983 | 0.032343507 | 0.974198114 | 0.997915577 |
| 1.177914665 | 0.03232713 | 0.974211174 | 0.997915577 |
| 0.287790614 | -0.032319382 | 0.974217352 | 0.997915577 |
| 0.556623223 | -0.032255413 | 0.974268366 | 0.997915577 |
| 0.380930503 | 0.032240019 | 0.974280642 | 0.997915577 |
| 0.305475516 | -0.032219561 | 0.974296957 | 0.997915577 |
| 0.267994095 | 0.032163465 | 0.974341692 | 0.997915577 |
| 3.227830945 | -0.032092413 | 0.974398353 | 0.997915577 |
| 0.701530302 | -0.032050929 | 0.974431436 | 0.997915577 |
| 1.668361802 | -0.032045667 | 0.974435633 | 0.997915577 |
| 1.769186517 | -0.032043608 | 0.974437275 | 0.997915577 |
| 0.347847265 | 0.031984169 | 0.974484676 | 0.997915577 |
| 0.459110748 | -0.031948235 | 0.974513333 | 0.997915577 |
| 1.191289588 | 0.031873472 | 0.974572955 | 0.997915577 |
| 2.089507433 | -0.031871987 | 0.974574138 | 0.997915577 |
| 0.22604981 | 0.031844378 | 0.974596156 | 0.997915577 |
| 0.148134548 | 0.031778532 | 0.974648667 | 0.997915577 |
| 0.235284571 | 0.031720663 | 0.974694817 | 0.997915577 |
| 3.230530917 | -0.03170692 | 0.974705776 | 0.997915577 |
| 0.116815751 | 0.031700754 | 0.974710694 | 0.997915577 |
| 0.340696417 | -0.031565988 | 0.974818168 | 0.997915577 |
| 0.115019913 | -0.031527603 | 0.974848779 | 0.997915577 |
| 1.552411363 | 0.031490019 | 0.974878752 | 0.997915577 |
| 0.279725311 | 0.031488424 | 0.974880024 | 0.997915577 |
| 0.611937802 | 0.031484527 | 0.974883132 | 0.997915577 |
| 0.247933808 | -0.031483604 | 0.974883868 | 0.997915577 |
| 0.341553852 | -0.031463098 | 0.974900221 | 0.997915577 |
| 0.815883268 | 0.0314515 | 0.974909471 | 0.997915577 |
| 1.13889802 | 0.03142948 | 0.974927031 | 0.997915577 |
| 1.708524491 | 0.031414348 | 0.974939099 | 0.997915577 |
| 0.601313983 | 0.031396685 | 0.974953184 | 0.997915577 |
| 0.300454894 | 0.031379124 | 0.974967189 | 0.997915577 |
| 0.523657181 | -0.031337176 | 0.975000643 | 0.997915577 |
| 2.186415487 | -0.031333045 | 0.975003937 | 0.997915577 |
| 0.380268351 | -0.031303693 | 0.975027345 | 0.997915577 |
| 3.228827991 | -0.031280874 | 0.975045544 | 0.997915577 |
| 0.107129766 | -0.031263424 | 0.975059459 | 0.997915577 |
| 0.412315217 | -0.031215394 | 0.975097763 | 0.997915577 |
| 0.139664353 | 0.031206161 | 0.975105126 | 0.997915577 |
| 2.694866721 | -0.031165674 | 0.975137415 | 0.997915577 |

| | | | |
|---|---|---|---|
| 0.28409297 | -0.031133354 | 0.97516319 | 0.997915577 |
| 2.784593694 | -0.031056092 | 0.975224806 | 0.997915577 |
| 2.105879069 | 0.031045637 | 0.975233144 | 0.997915577 |
| 1.94660522 | -0.031007176 | 0.975263817 | 0.997915577 |
| 0.248864257 | -0.030942944 | 0.975315042 | 0.997915577 |
| 0.379938232 | 0.03093417 | 0.975322039 | 0.997915577 |
| 1.606299604 | 0.030876465 | 0.975368059 | 0.997915577 |
| 0.569127138 | 0.030863871 | 0.975378103 | 0.997915577 |
| 1.613790186 | -0.030859655 | 0.975381465 | 0.997915577 |
| 0.309359458 | 0.030838722 | 0.97539816 | 0.997915577 |
| 0.738874455 | 0.03082958 | 0.97540545 | 0.997915577 |
| 3.230812024 | 0.030781702 | 0.975443633 | 0.997915577 |
| 2.688457517 | 0.030699455 | 0.975509226 | 0.997915577 |
| 2.726268528 | -0.030587293 | 0.975598676 | 0.997915577 |
| 1.02832941 | 0.030582718 | 0.975602325 | 0.997915577 |
| 0.32020827 | -0.030555581 | 0.975623967 | 0.997915577 |
| 0.221302292 | -0.030478952 | 0.97568508 | 0.997915577 |
| 2.16421204 | -0.030442609 | 0.975714064 | 0.997915577 |
| 2.727953821 | 0.030432522 | 0.975722108 | 0.997915577 |
| 0.521875139 | 0.03040389 | 0.975744943 | 0.997915577 |
| 0.116110937 | 0.030386814 | 0.975758561 | 0.997915577 |
| 0.301991473 | 0.030372187 | 0.975770226 | 0.997915577 |
| 0.364768173 | 0.030357017 | 0.975782325 | 0.997915577 |
| 0.915590855 | -0.0303425 | 0.975793902 | 0.997915577 |
| 2.276246962 | -0.030304129 | 0.975824503 | 0.997915577 |
| 0.398330443 | 0.030269552 | 0.975852079 | 0.997915577 |
| 1.596426402 | -0.030261888 | 0.975858192 | 0.997915577 |
| 1.610156367 | -0.030226033 | 0.975886787 | 0.997915577 |
| 3.231508622 | -0.0302024 | 0.975905635 | 0.997915577 |
| 2.70747719 | 0.030171982 | 0.975929893 | 0.997915577 |
| 1.580252951 | 0.030120501 | 0.975970951 | 0.997915577 |
| 0.27949121 | -0.030100248 | 0.975987103 | 0.997915577 |
| 0.246853357 | 0.03006349 | 0.976016418 | 0.997915577 |
| 3.233916357 | -0.030009318 | 0.976059622 | 0.997915577 |
| 1.600522425 | -0.029976412 | 0.976085865 | 0.997915577 |
| 0.706779247 | -0.029899973 | 0.976146827 | 0.997915577 |
| 2.164157807 | -0.029871809 | 0.976169289 | 0.997915577 |
| 0.855579518 | -0.029866726 | 0.976173343 | 0.997915577 |
| 3.235136189 | 0.029848971 | 0.976187503 | 0.997915577 |
| 0.146424248 | -0.029842236 | 0.976192874 | 0.997915577 |
| 0.427071998 | 0.029825942 | 0.976205869 | 0.997915577 |
| 2.124654345 | 0.029813588 | 0.976215722 | 0.997915577 |
| 2.815957604 | -0.02979492 | 0.97623061 | 0.997915577 |
| 0.308044897 | -0.02977258 | 0.976248427 | 0.997915577 |
| 1.151190527 | -0.029766489 | 0.976253284 | 0.997915577 |

| | | | |
|---|---|---|---|
| 3.234316549 | -0.029763506 | 0.976255664 | 0.997915577 |
| 0.160248145 | -0.029709676 | 0.976298595 | 0.997915577 |
| 0.396190767 | 0.029639515 | 0.97635455 | 0.997915577 |
| 1.606242786 | 0.029607739 | 0.976379893 | 0.997915577 |
| 0.307855166 | -0.029605214 | 0.976381907 | 0.997915577 |
| 0.121172171 | -0.029589749 | 0.976394241 | 0.997915577 |
| 1.656803199 | -0.029548017 | 0.976427523 | 0.997915577 |
| 0.921838429 | -0.029521776 | 0.976448451 | 0.997915577 |
| 3.230512568 | -0.029462713 | 0.976495557 | 0.997915577 |
| 1.154664958 | -0.029435889 | 0.97651695 | 0.997915577 |
| 2.154234323 | -0.029410647 | 0.976537081 | 0.997915577 |
| 0.074203713 | -0.029409 | 0.976538395 | 0.997915577 |
| 0.502390012 | -0.029377762 | 0.976563308 | 0.997915577 |
| 2.116283096 | -0.029363624 | 0.976574584 | 0.997915577 |
| 3.232764619 | 0.029339321 | 0.976593967 | 0.997915577 |
| 0.617043886 | -0.029297189 | 0.976627569 | 0.997915577 |
| 2.694425941 | -0.029284254 | 0.976637885 | 0.997915577 |
| 2.106402021 | -0.029240179 | 0.976673037 | 0.997915577 |
| 2.188391639 | -0.029225307 | 0.976684898 | 0.997915577 |
| 0.36327492 | 0.029151927 | 0.976743422 | 0.997945321 |
| 0.45721715 | 0.029127255 | 0.976763098 | 0.997945321 |
| 3.227576133 | -0.02904615 | 0.976827784 | 0.997981323 |
| 0.14256042 | 0.0289494 | 0.976904947 | 0.997981323 |
| 0.524522052 | 0.028944722 | 0.976908678 | 0.997981323 |
| 1.282057057 | 0.028909021 | 0.976937151 | 0.997981323 |
| 0.447784771 | -0.028817434 | 0.977010196 | 0.997981323 |
| 3.229832583 | -0.028783524 | 0.977037242 | 0.997981323 |
| 3.232332282 | 0.028755079 | 0.977059928 | 0.997981323 |
| 0.382547053 | -0.028687563 | 0.977113776 | 0.997981323 |
| 1.055676163 | -0.028680705 | 0.977119245 | 0.997981323 |
| 0.504911632 | -0.02861557 | 0.977171194 | 0.997981323 |
| 1.712502159 | 0.028541432 | 0.977230323 | 0.997981323 |
| 0.144691774 | -0.028527598 | 0.977241357 | 0.997981323 |
| 1.632474492 | 0.028525689 | 0.977242879 | 0.997981323 |
| 1.214384604 | 0.028502223 | 0.977261595 | 0.997981323 |
| 0.669180122 | -0.028498165 | 0.977264831 | 0.997981323 |
| 2.672390068 | -0.028491515 | 0.977270135 | 0.997981323 |
| 0.78881364 | -0.028479188 | 0.977279967 | 0.997981323 |
| 0.329633344 | -0.028468833 | 0.977288226 | 0.997981323 |
| 2.14965025 | -0.028428647 | 0.977320277 | 0.997981323 |
| 0.107895594 | -0.028356695 | 0.977377662 | 0.997981323 |
| 1.017183714 | -0.028296636 | 0.977425563 | 0.997981323 |
| 0.12773144 | -0.02827459 | 0.977443146 | 0.997981323 |
| 0.288655847 | -0.028226354 | 0.977481619 | 0.997981323 |
| 0.63637615 | -0.028221454 | 0.977485526 | 0.997981323 |

| | | | |
|---|---|---|---|
| 0.462028231 | -0.028211649 | 0.977493346 | 0.997981323 |
| 0.076778881 | -0.028204145 | 0.977499331 | 0.997981323 |
| 0.366313472 | 0.028186381 | 0.9775135 | 0.997981323 |
| 1.689211616 | -0.028172647 | 0.977524453 | 0.997981323 |
| 0.538132527 | -0.028160043 | 0.977534506 | 0.997981323 |
| 1.533941138 | -0.02813636 | 0.977553394 | 0.997981323 |
| 0.793206016 | -0.028087709 | 0.977592197 | 0.997981323 |
| 1.076156479 | 0.02804473 | 0.977626476 | 0.997981323 |
| 2.701838139 | -0.028037938 | 0.977631893 | 0.997981323 |
| 0.116133796 | -0.028036686 | 0.977632892 | 0.997981323 |
| 0.981645105 | 0.027918548 | 0.977727115 | 0.998034621 |
| 0.786652292 | 0.027884735 | 0.977754084 | 0.998034621 |
| 3.232355207 | -0.027878892 | 0.977758744 | 0.998034621 |
| 0.078013038 | -0.027755203 | 0.977857395 | 0.99807062 |
| 2.7351614 | 0.027677534 | 0.977919342 | 0.99807062 |
| 0.582686491 | 0.027628929 | 0.977958108 | 0.99807062 |
| 2.089914419 | 0.027561409 | 0.978011961 | 0.99807062 |
| 3.231261923 | 0.027555115 | 0.978016981 | 0.99807062 |
| 0.393628909 | -0.027480571 | 0.978076436 | 0.99807062 |
| 0.229112983 | -0.027454259 | 0.978097422 | 0.99807062 |
| 2.766105466 | 0.027445868 | 0.978104115 | 0.99807062 |
| 2.698226186 | -0.027440106 | 0.97810871 | 0.99807062 |
| 0.444216028 | -0.027437026 | 0.978111167 | 0.99807062 |
| 3.231630144 | -0.027375448 | 0.978160281 | 0.99807062 |
| 3.229979526 | 0.027333836 | 0.97819347 | 0.99807062 |
| 0.268985011 | 0.02732183 | 0.978203046 | 0.99807062 |
| 1.096970441 | 0.027317548 | 0.97820646 | 0.99807062 |
| 2.128392914 | 0.027267815 | 0.978246127 | 0.99807062 |
| 0.160879609 | -0.027239751 | 0.978268511 | 0.99807062 |
| 2.686916782 | 0.027190603 | 0.978307711 | 0.99807062 |
| 0.134633019 | -0.02708304 | 0.978393502 | 0.99807062 |
| 3.232586707 | -0.027053032 | 0.978417436 | 0.99807062 |
| 0.215065842 | -0.027025741 | 0.978439203 | 0.99807062 |
| 1.648579417 | 0.027012335 | 0.978449896 | 0.99807062 |
| 3.230743358 | -0.026998367 | 0.978461037 | 0.99807062 |
| 1.067924333 | -0.026991324 | 0.978466654 | 0.99807062 |
| 1.595485365 | 0.026987503 | 0.978469702 | 0.99807062 |
| 0.409804049 | -0.02693765 | 0.978509464 | 0.99807062 |
| 0.127781771 | 0.026929822 | 0.978515708 | 0.99807062 |
| 2.802813106 | 0.026924092 | 0.978520277 | 0.99807062 |
| 2.096215155 | 0.026895759 | 0.978542876 | 0.99807062 |
| 2.686233457 | -0.026892967 | 0.978545103 | 0.99807062 |
| 3.230077548 | -0.026880552 | 0.978555005 | 0.99807062 |
| 0.12109854 | -0.026815092 | 0.978607216 | 0.99807062 |
| 3.227797138 | -0.026799166 | 0.978619918 | 0.99807062 |

| | | | |
|---|---|---|---|
| 1.627922213 | 0.026706261 | 0.978694019 | 0.99807062 |
| 2.104368007 | -0.026678333 | 0.978716295 | 0.99807062 |
| 0.118905988 | 0.026640431 | 0.978746526 | 0.99807062 |
| 0.723116547 | -0.026626347 | 0.978757759 | 0.99807062 |
| 0.598875908 | 0.026620789 | 0.978762192 | 0.99807062 |
| 0.392676549 | 0.026612171 | 0.978769065 | 0.99807062 |
| 0.773379893 | 0.02657921 | 0.978795355 | 0.99807062 |
| 0.684426599 | -0.026574982 | 0.978798728 | 0.99807062 |
| 0.886160676 | -0.026572787 | 0.978800478 | 0.99807062 |
| 1.082760604 | 0.026488472 | 0.978867728 | 0.998078472 |
| 0.229507082 | -0.02646535 | 0.978886171 | 0.998078472 |
| 1.103037273 | -0.026443775 | 0.978903379 | 0.998078472 |
| 3.232493538 | 0.026409994 | 0.978930323 | 0.998078472 |
| 0.241800685 | 0.026350095 | 0.978978099 | 0.998078472 |
| 0.217050809 | -0.026272827 | 0.979039728 | 0.998078472 |
| 0.311967276 | 0.02625596 | 0.979053182 | 0.998078472 |
| 0.211442452 | -0.026173004 | 0.979119348 | 0.998078472 |
| 0.358857122 | -0.026136005 | 0.979148859 | 0.998078472 |
| 1.419102822 | 0.026111692 | 0.979168251 | 0.998078472 |
| 1.604825231 | 0.02608264 | 0.979191424 | 0.998078472 |
| 0.269268585 | -0.026049965 | 0.979217486 | 0.998078472 |
| 0.465040906 | 0.026013838 | 0.979246301 | 0.998078472 |
| 0.655024331 | -0.025970705 | 0.979280705 | 0.998078472 |
| 0.414253566 | -0.025964446 | 0.979285697 | 0.998078472 |
| 2.710122817 | 0.02595355 | 0.979294388 | 0.998078472 |
| 2.188514514 | -0.025937286 | 0.97930736 | 0.998078472 |
| 0.138032376 | -0.025919472 | 0.979321569 | 0.998078472 |
| 0.122772176 | 0.025856416 | 0.979371863 | 0.998078472 |
| 1.163282883 | 0.025766961 | 0.979443214 | 0.998078472 |
| 2.684655983 | 0.025765382 | 0.979444474 | 0.998078472 |
| 0.231712124 | -0.025721743 | 0.979479281 | 0.998078472 |
| 1.079371385 | 0.025706782 | 0.979491214 | 0.998078472 |
| 2.092479616 | -0.025682984 | 0.979510196 | 0.998078472 |
| 2.693483438 | -0.025676128 | 0.979515664 | 0.998078472 |
| 2.187017549 | -0.025661244 | 0.979527537 | 0.998078472 |
| 3.23176293 | 0.025650604 | 0.979536023 | 0.998078472 |
| 0.193694691 | -0.025649237 | 0.979537113 | 0.998078472 |
| 0.171164487 | 0.025599503 | 0.979576783 | 0.998078472 |
| 0.337966826 | 0.025563403 | 0.979605576 | 0.998078472 |
| 0.192830983 | -0.025506873 | 0.979650666 | 0.998078472 |
| 0.420802317 | -0.025495546 | 0.979659701 | 0.998078472 |
| 0.51430919 | -0.02549504 | 0.979660105 | 0.998078472 |
| 0.310061603 | -0.025488843 | 0.979665048 | 0.998078472 |
| 1.58224144 | 0.02548594 | 0.979667363 | 0.998078472 |
| 0.260232151 | -0.025446057 | 0.979699175 | 0.998085872 |

| | | | |
|---|---|---|---|
| 0.343315419 | -0.025289602 | 0.979823968 | 0.998187995 |
| 0.076299279 | 0.0251383 | 0.979944651 | 0.998253049 |
| 0.301380809 | -0.024930199 | 0.98011064 | 0.998253049 |
| 1.131293029 | 0.024866359 | 0.980161561 | 0.998253049 |
| 2.067314742 | -0.024846653 | 0.980177279 | 0.998253049 |
| 0.125195809 | 0.024828293 | 0.980191924 | 0.998253049 |
| 0.488221183 | 0.024786433 | 0.980225313 | 0.998253049 |
| 1.394687928 | -0.02474133 | 0.980261289 | 0.998253049 |
| 1.628486703 | -0.024697201 | 0.980296487 | 0.998253049 |
| 0.185172372 | 0.024681323 | 0.980309153 | 0.998253049 |
| 0.352847954 | -0.024661365 | 0.980325072 | 0.998253049 |
| 0.293812384 | 0.024598849 | 0.980374937 | 0.998253049 |
| 2.686473463 | 0.024574594 | 0.980394284 | 0.998253049 |
| 0.310210492 | -0.024548769 | 0.980414883 | 0.998253049 |
| 0.242064758 | 0.024503487 | 0.980451002 | 0.998253049 |
| 0.496008564 | -0.024495423 | 0.980457434 | 0.998253049 |
| 1.03107022 | 0.024462023 | 0.980484076 | 0.998253049 |
| 0.870584147 | 0.024461484 | 0.980484505 | 0.998253049 |
| 1.555393539 | -0.024456113 | 0.98048879 | 0.998253049 |
| 0.284119842 | 0.024444851 | 0.980497773 | 0.998253049 |
| 0.527021453 | -0.024432676 | 0.980507484 | 0.998253049 |
| 0.242999447 | -0.024381281 | 0.98054848 | 0.998253049 |
| 0.101512892 | -0.02437645 | 0.980552333 | 0.998253049 |
| 2.697825824 | -0.024376127 | 0.98055259 | 0.998253049 |
| 0.591144101 | 0.024371226 | 0.9805565 | 0.998253049 |
| 0.659662238 | -0.02436614 | 0.980560557 | 0.998253049 |
| 0.407813004 | -0.024352419 | 0.980571501 | 0.998253049 |
| 3.229512786 | 0.024298907 | 0.980614185 | 0.998253049 |
| 2.061389504 | -0.024202902 | 0.980690763 | 0.998253049 |
| 2.762102906 | 0.024166002 | 0.980720196 | 0.998253049 |
| 0.278541547 | -0.024124513 | 0.98075329 | 0.998253049 |
| 0.377891888 | 0.024120938 | 0.980756142 | 0.998253049 |
| 0.119084903 | 0.024101721 | 0.98077147 | 0.998253049 |
| 2.689422938 | 0.024095595 | 0.980776357 | 0.998253049 |
| 0.199505167 | 0.02407807 | 0.980790336 | 0.998253049 |
| 0.117903279 | 0.024041845 | 0.980819231 | 0.998253049 |
| 0.192092575 | -0.024007595 | 0.980846551 | 0.998253049 |
| 0.237982789 | 0.024006321 | 0.980847567 | 0.998253049 |
| 0.287892281 | -0.023904279 | 0.980928961 | 0.998253049 |
| 2.088108047 | 0.023865016 | 0.980960279 | 0.998253049 |
| 0.220600048 | 0.023778233 | 0.981029503 | 0.998253049 |
| 0.586735685 | -0.023710855 | 0.981083247 | 0.998253049 |
| 1.654951637 | 0.023680867 | 0.981107168 | 0.998253049 |
| 1.118589503 | -0.023646619 | 0.981134486 | 0.998253049 |
| 0.745971287 | 0.023631713 | 0.981146376 | 0.998253049 |

| | | | |
|---|---|---|---|
| 0.408071222 | 0.023609858 | 0.981163809 | 0.998253049 |
| 3.230870163 | 0.023597507 | 0.981173661 | 0.998253049 |
| 0.120348028 | -0.023592909 | 0.981177328 | 0.998253049 |
| 0.237841049 | 0.02357461 | 0.981191925 | 0.998253049 |
| 0.669215346 | -0.023568816 | 0.981196546 | 0.998253049 |
| 0.095044859 | 0.023543094 | 0.981217064 | 0.998253049 |
| 2.727490092 | -0.023534779 | 0.981223697 | 0.998253049 |
| 0.810272399 | -0.023519677 | 0.981235743 | 0.998253049 |
| 0.407584969 | 0.023518691 | 0.981236529 | 0.998253049 |
| 0.637450456 | 0.023515436 | 0.981239126 | 0.998253049 |
| 0.671070876 | -0.023512867 | 0.981241175 | 0.998253049 |
| 0.591263265 | 0.023485805 | 0.981262761 | 0.998253049 |
| 0.163362217 | 0.02345383 | 0.981288266 | 0.998254018 |
| 3.236209142 | 0.023377569 | 0.981349098 | 0.998285151 |
| 0.315716373 | -0.0233539 | 0.981367977 | 0.998285151 |
| 0.132005176 | -0.023212742 | 0.981480574 | 0.998305975 |
| 0.118116768 | 0.023177733 | 0.981508501 | 0.998305975 |
| 1.000834667 | 0.023098801 | 0.981571462 | 0.998305975 |
| 0.44859131 | -0.023071282 | 0.981593413 | 0.998305975 |
| 1.66161753 | 0.023065831 | 0.981597762 | 0.998305975 |
| 0.191088284 | -0.023004882 | 0.981646379 | 0.998305975 |
| 2.165110146 | 0.022930441 | 0.981705759 | 0.998305975 |
| 0.114092553 | -0.022902774 | 0.981727828 | 0.998305975 |
| 0.158555057 | -0.022869606 | 0.981754285 | 0.998305975 |
| 0.262615145 | -0.022852552 | 0.981767888 | 0.998305975 |
| 0.697399864 | -0.022820783 | 0.98179323 | 0.998305975 |
| 0.226309292 | 0.022804659 | 0.981806092 | 0.998305975 |
| 2.182733101 | -0.022791288 | 0.981816758 | 0.998305975 |
| 0.613704217 | -0.022774762 | 0.98182994 | 0.998305975 |
| 1.538657957 | 0.022759165 | 0.981842381 | 0.998305975 |
| 0.140685631 | 0.022723083 | 0.981871163 | 0.998305975 |
| 0.113329373 | 0.022646248 | 0.981932453 | 0.998305975 |
| 0.219188953 | -0.022624988 | 0.981949411 | 0.998305975 |
| 0.315144524 | -0.022618577 | 0.981954525 | 0.998305975 |
| 0.6376346 | -0.022547085 | 0.982011553 | 0.998305975 |
| 1.02014749 | 0.022542996 | 0.982014815 | 0.998305975 |
| 0.530546735 | -0.022492463 | 0.982055125 | 0.998305975 |
| 1.684125448 | -0.02249159 | 0.982055821 | 0.998305975 |
| 0.572803696 | -0.022479358 | 0.982065577 | 0.998305975 |
| 0.572803696 | -0.022479358 | 0.982065577 | 0.998305975 |
| 0.135060563 | 0.022465783 | 0.982076406 | 0.998305975 |
| 0.295529933 | 0.022462178 | 0.982079282 | 0.998305975 |
| 3.228916879 | -0.02244298 | 0.982094596 | 0.998305975 |
| 1.595057957 | 0.022426104 | 0.982108058 | 0.998305975 |
| 0.264287285 | -0.022404789 | 0.98212506 | 0.998305975 |

| | | | |
|---|---|---|---|
| 0.14328339 | -0.022364042 | 0.982157564 | 0.998314055 |
| 3.231941859 | -0.022243082 | 0.982254052 | 0.998387171 |
| 2.047763064 | 0.022146697 | 0.982330937 | 0.998440359 |
| 0.169948659 | -0.02202852 | 0.982425206 | 0.998511212 |
| 0.284635881 | 0.021948691 | 0.982488884 | 0.998526406 |
| 1.55560751 | 0.021934482 | 0.982500219 | 0.998526406 |
| 3.232389615 | -0.021917416 | 0.982513832 | 0.998526406 |
| 0.397485737 | 0.021837649 | 0.982577462 | 0.998557806 |
| 0.351742032 | 0.021817106 | 0.982593849 | 0.998557806 |
| 0.605497793 | 0.021704631 | 0.98268357 | 0.998606241 |
| 0.727030743 | -0.021695778 | 0.982690632 | 0.998606241 |
| 0.575656559 | 0.021628068 | 0.982744644 | 0.998635311 |
| 1.008905577 | -0.021598334 | 0.982768362 | 0.998635311 |
| 1.093199493 | 0.021527959 | 0.982824501 | 0.998660118 |
| 2.717096623 | -0.021506147 | 0.9828419 | 0.998660118 |
| 0.516243351 | 0.021386934 | 0.982936997 | 0.998684782 |
| 1.685927243 | 0.021382098 | 0.982940854 | 0.998684782 |
| 0.292359113 | 0.021378634 | 0.982943617 | 0.998684782 |
| 1.531517133 | -0.021343762 | 0.982971435 | 0.998684782 |
| 0.355908534 | 0.021180217 | 0.983101895 | 0.998684782 |
| 3.230923887 | 0.021097593 | 0.983167805 | 0.998684782 |
| 0.367368385 | 0.021096518 | 0.983168662 | 0.998684782 |
| 0.419339649 | 0.021086862 | 0.983176365 | 0.998684782 |
| 0.686291638 | -0.021059843 | 0.983197919 | 0.998684782 |
| 0.951544206 | -0.021028131 | 0.983223215 | 0.998684782 |
| 3.230141998 | 0.020950838 | 0.983284872 | 0.998684782 |
| 1.182282511 | 0.020933016 | 0.98329909 | 0.998684782 |
| 0.321446645 | 0.020927983 | 0.983303104 | 0.998684782 |
| 1.07441733 | -0.020910025 | 0.983317429 | 0.998684782 |
| 0.512226022 | -0.020894326 | 0.983329953 | 0.998684782 |
| 2.646572409 | -0.020875456 | 0.983345005 | 0.998684782 |
| 3.234247354 | 0.020835535 | 0.983376851 | 0.998684782 |
| 2.710913846 | 0.020827752 | 0.98338306 | 0.998684782 |
| 0.668903753 | -0.020809144 | 0.983397904 | 0.998684782 |
| 1.085965776 | 0.020789967 | 0.983413201 | 0.998684782 |
| 2.697704493 | 0.020781088 | 0.983420284 | 0.998684782 |
| 3.230076516 | -0.020772771 | 0.983426919 | 0.998684782 |
| 0.740422197 | -0.0207675 | 0.983431123 | 0.998684782 |
| 0.502020936 | -0.020713849 | 0.983473921 | 0.998703299 |
| 0.427710011 | -0.020616984 | 0.983551192 | 0.998740204 |
| 0.053365691 | -0.020594555 | 0.983569084 | 0.998740204 |
| 0.320649656 | 0.020575911 | 0.983583957 | 0.998740204 |
| 0.215001191 | 0.020517964 | 0.983630182 | 0.998760624 |
| 0.150578417 | -0.020489113 | 0.983653197 | 0.998760624 |
| 0.868638926 | 0.02042906 | 0.983701102 | 0.998784323 |

| | | | |
|---|---|---|---|
| 0.482777883 | 0.020388909 | 0.983733132 | 0.998791901 |
| 0.438628784 | 0.02034011 | 0.983772059 | 0.998806482 |
| 1.14373808 | 0.020283401 | 0.983817297 | 0.998811834 |
| 0.74779684 | -0.020271911 | 0.983826463 | 0.998811834 |
| 1.792230636 | 0.020225271 | 0.983863669 | 0.998813115 |
| 3.232849812 | 0.020059349 | 0.983996029 | 0.998813115 |
| 1.576203296 | -0.01987643 | 0.984141947 | 0.998813115 |
| 2.804562737 | -0.019867952 | 0.984148711 | 0.998813115 |
| 0.645841621 | -0.01985723 | 0.984157264 | 0.998813115 |
| 2.082074558 | -0.019806184 | 0.984197985 | 0.998813115 |
| 0.417020223 | 0.019801422 | 0.984201783 | 0.998813115 |
| 0.072544045 | 0.019794966 | 0.984206934 | 0.998813115 |
| 2.194466418 | -0.019785814 | 0.984214234 | 0.998813115 |
| 0.559000899 | -0.019749517 | 0.98424319 | 0.998813115 |
| 0.314789252 | 0.019722176 | 0.984265 | 0.998813115 |
| 1.090789711 | -0.019689743 | 0.984290873 | 0.998813115 |
| 2.110709168 | 0.019660151 | 0.98431448 | 0.998813115 |
| 1.127842422 | 0.019621207 | 0.984345546 | 0.998813115 |
| 0.626971658 | 0.019609007 | 0.984355279 | 0.998813115 |
| 2.732681366 | 0.019608602 | 0.984355602 | 0.998813115 |
| 0.60349678 | 0.019587907 | 0.984372111 | 0.998813115 |
| 1.616696583 | 0.019581456 | 0.984377257 | 0.998813115 |
| 1.616541099 | 0.01956208 | 0.984392714 | 0.998813115 |
| 0.442536362 | 0.019551814 | 0.984400903 | 0.998813115 |
| 3.237803904 | 0.019532735 | 0.984416123 | 0.998813115 |
| 0.410493317 | 0.019470482 | 0.984465784 | 0.998813115 |
| 0.359850357 | 0.019415494 | 0.984509651 | 0.998813115 |
| 0.359850357 | 0.019415494 | 0.984509651 | 0.998813115 |
| 0.359850357 | 0.019415494 | 0.984509651 | 0.998813115 |
| 0.904110267 | 0.019409304 | 0.984514589 | 0.998813115 |
| 2.657464227 | 0.019397712 | 0.984523836 | 0.998813115 |
| 1.628595961 | 0.019360538 | 0.98455349 | 0.998813115 |
| 1.22175549 | 0.019338202 | 0.984571309 | 0.998813115 |
| 3.230234604 | -0.019270845 | 0.984625042 | 0.998813115 |
| 0.184667218 | 0.019195198 | 0.984685388 | 0.998813115 |
| 0.262002484 | -0.019130687 | 0.984736851 | 0.998813115 |
| 2.762320391 | 0.019062949 | 0.984790888 | 0.998813115 |
| 0.289474532 | 0.019049945 | 0.984801262 | 0.998813115 |
| 0.097515577 | -0.019016837 | 0.984827674 | 0.998813115 |
| 0.332336446 | 0.018998833 | 0.984842036 | 0.998813115 |
| 0.587902964 | -0.018996266 | 0.984844084 | 0.998813115 |
| 1.64806918 | -0.018979814 | 0.984857209 | 0.998813115 |
| 0.186907659 | -0.018935892 | 0.984892247 | 0.998813115 |
| 0.977922026 | 0.01893034 | 0.984896676 | 0.998813115 |
| 0.219052833 | 0.018804474 | 0.984997085 | 0.998813115 |

| | | | |
|---|---|---|---|
| 1.071918839 | 0.018799583 | 0.985000986 | 0.998813115 |
| 1.652318956 | -0.018756261 | 0.985035546 | 0.998813115 |
| 0.127146817 | 0.018740284 | 0.985048292 | 0.998813115 |
| 0.212574993 | -0.01869275 | 0.985086212 | 0.998813115 |
| 2.156173059 | -0.018692742 | 0.985086219 | 0.998813115 |
| 1.174894525 | -0.018665358 | 0.985108063 | 0.998813115 |
| 0.348109889 | 0.018644944 | 0.985124349 | 0.998813115 |
| 0.326691804 | 0.018598602 | 0.985161318 | 0.998813115 |
| 0.278109161 | 0.018588331 | 0.985169512 | 0.998813115 |
| 0.183126177 | 0.018574893 | 0.985180232 | 0.998813115 |
| 0.123671349 | 0.018574738 | 0.985180355 | 0.998813115 |
| 1.620280608 | 0.018547254 | 0.985202281 | 0.998813115 |
| 0.248017954 | 0.018520656 | 0.9852235 | 0.998813115 |
| 0.252626556 | 0.018519928 | 0.98522408 | 0.998813115 |
| 0.334324168 | 0.018506825 | 0.985234533 | 0.998813115 |
| 0.180066656 | -0.01848529 | 0.985251712 | 0.998813115 |
| 0.376874778 | 0.018480201 | 0.985255772 | 0.998813115 |
| 2.777328625 | 0.018453427 | 0.985277131 | 0.998813115 |
| 1.16821292 | -0.018184758 | 0.985491462 | 0.998936332 |
| 0.828131082 | -0.018122083 | 0.985541461 | 0.998936332 |
| 3.235194694 | -0.018029861 | 0.985615031 | 0.998936332 |
| 2.027473202 | -0.017984807 | 0.985650973 | 0.998936332 |
| 0.217441844 | 0.017969999 | 0.985662787 | 0.998936332 |
| 1.602405487 | -0.017850875 | 0.985757819 | 0.998936332 |
| 0.234810446 | 0.017838652 | 0.98576757 | 0.998936332 |
| 0.274071471 | 0.017807751 | 0.985792222 | 0.998936332 |
| 0.151213985 | 0.017806709 | 0.985793053 | 0.998936332 |
| 0.203400065 | -0.017796393 | 0.985801282 | 0.998936332 |
| 0.554515941 | -0.017792084 | 0.98580472 | 0.998936332 |
| 0.195620955 | 0.017789189 | 0.98580703 | 0.998936332 |
| 3.240629954 | -0.017787757 | 0.985808172 | 0.998936332 |
| 2.759832694 | -0.017786303 | 0.985809332 | 0.998936332 |
| 1.149359358 | -0.017783486 | 0.985811579 | 0.998936332 |
| 0.317646383 | 0.017761797 | 0.985828881 | 0.998936332 |
| 3.236708937 | -0.017738846 | 0.985847191 | 0.998936332 |
| 0.246769273 | 0.017719509 | 0.985862617 | 0.998936332 |
| 0.338584196 | -0.017715903 | 0.985865494 | 0.998936332 |
| 1.545607047 | -0.017623314 | 0.985939358 | 0.99897054 |
| 0.857799164 | 0.01761063 | 0.985949477 | 0.99897054 |
| 1.6740179 | 0.017486732 | 0.986048317 | 0.99897054 |
| 1.599602681 | 0.017480347 | 0.986053412 | 0.99897054 |
| 0.474361161 | -0.017465349 | 0.986065376 | 0.99897054 |
| 0.746983292 | 0.017429174 | 0.986094235 | 0.99897054 |
| 2.059492385 | -0.017377702 | 0.986135298 | 0.99897054 |
| 0.481630909 | 0.017267818 | 0.986222959 | 0.99897054 |

| | | | |
|---|---|---|---|
| 0.401176619 | -0.017107958 | 0.986350491 | 0.99897054 |
| 2.69997472 | -0.017072571 | 0.986378721 | 0.99897054 |
| 1.299836245 | -0.01704653 | 0.986399496 | 0.99897054 |
| 0.494812514 | 0.017010734 | 0.986428052 | 0.99897054 |
| 3.229773782 | -0.01693775 | 0.986486277 | 0.99897054 |
| 2.696698601 | 0.016921799 | 0.986499002 | 0.99897054 |
| 2.101474683 | -0.016918813 | 0.986501385 | 0.99897054 |
| 0.719190162 | 0.01679731 | 0.986598316 | 0.99897054 |
| 1.094854534 | 0.016775468 | 0.986615741 | 0.99897054 |
| 2.135282102 | 0.016708568 | 0.986669112 | 0.99897054 |
| 0.280904231 | -0.016703816 | 0.986672903 | 0.99897054 |
| 1.071994454 | 0.01656692 | 0.986782115 | 0.99897054 |
| 2.125397214 | 0.016495431 | 0.986839147 | 0.99897054 |
| 2.156850492 | 0.016426505 | 0.986894135 | 0.99897054 |
| 0.164963801 | 0.016422675 | 0.98689719 | 0.99897054 |
| 0.663763035 | -0.016421019 | 0.986898511 | 0.99897054 |
| 1.118690787 | 0.01641961 | 0.986899635 | 0.99897054 |
| 0.73977755 | -0.016365123 | 0.986943104 | 0.99897054 |
| 0.37991453 | -0.016359466 | 0.986947617 | 0.99897054 |
| 2.663709495 | -0.016335607 | 0.986966651 | 0.99897054 |
| 2.226239713 | 0.016217908 | 0.987060549 | 0.99897054 |
| 0.554031624 | 0.016217813 | 0.987060624 | 0.99897054 |
| 2.109017453 | 0.016137625 | 0.987124597 | 0.99897054 |
| 1.233493922 | 0.016107228 | 0.987148847 | 0.99897054 |
| 0.238079718 | -0.016069522 | 0.987178928 | 0.99897054 |
| 0.155574565 | -0.01604908 | 0.987195237 | 0.99897054 |
| 0.119751005 | 0.015975775 | 0.987253718 | 0.99897054 |
| 0.659116071 | -0.015931061 | 0.98728939 | 0.99897054 |
| 0.204982711 | -0.015930667 | 0.987289705 | 0.99897054 |
| 1.594722719 | -0.01592475 | 0.987294425 | 0.99897054 |
| 1.638930539 | 0.015863019 | 0.987343673 | 0.99897054 |
| 0.190833612 | 0.015836231 | 0.987365044 | 0.99897054 |
| 1.200999421 | -0.015832842 | 0.987367747 | 0.99897054 |
| 0.497645741 | 0.015797551 | 0.987395902 | 0.99897054 |
| 0.120284459 | 0.015796526 | 0.98739672 | 0.99897054 |
| 0.262277719 | -0.015753477 | 0.987431064 | 0.99897054 |
| 0.749197495 | -0.015748827 | 0.987434773 | 0.99897054 |
| 2.722565318 | -0.015739649 | 0.987442096 | 0.99897054 |
| 0.538285838 | -0.015699961 | 0.987473758 | 0.99897054 |
| 0.268563682 | -0.015697479 | 0.987475739 | 0.99897054 |
| 0.798014072 | 0.015692903 | 0.987479389 | 0.99897054 |
| 0.273576681 | 0.01564067 | 0.987521059 | 0.99897054 |
| 1.124737608 | -0.015633482 | 0.987526794 | 0.99897054 |
| 3.231192804 | -0.015616797 | 0.987540105 | 0.99897054 |
| 0.540368927 | -0.015579099 | 0.98757018 | 0.99897054 |

| | | | |
|---|---|---|---|
| 0.540368927 | -0.015579099 | 0.98757018 | 0.99897054 |
| 0.364457069 | 0.01552213 | 0.987615629 | 0.99897054 |
| 2.119966865 | 0.015480984 | 0.987648455 | 0.99897054 |
| 0.143094308 | -0.015422767 | 0.9876949 | 0.99897054 |
| 0.154572307 | -0.015414163 | 0.987701765 | 0.99897054 |
| 0.166426848 | 0.015398556 | 0.987714216 | 0.99897054 |
| 2.687717775 | -0.015369148 | 0.987737677 | 0.99897054 |
| 0.399249409 | -0.015363919 | 0.987741849 | 0.99897054 |
| 0.431268448 | -0.015352048 | 0.987751319 | 0.99897054 |
| 3.237467811 | 0.015335113 | 0.98776483 | 0.99897054 |
| 2.09364376 | 0.015301878 | 0.987791344 | 0.99897054 |
| 0.303346231 | -0.01524048 | 0.987840327 | 0.99897054 |
| 3.240110433 | -0.015218228 | 0.987858079 | 0.99897054 |
| 0.153961817 | 0.015211566 | 0.987863394 | 0.99897054 |
| 1.249908812 | -0.015192682 | 0.98787846 | 0.99897054 |
| 1.21558707 | -0.01514939 | 0.987912998 | 0.99897054 |
| 0.318744485 | -0.015100676 | 0.987951862 | 0.99897054 |
| 0.318744485 | -0.015100676 | 0.987951862 | 0.99897054 |
| 0.318744485 | -0.015100676 | 0.987951862 | 0.99897054 |
| 0.318744485 | -0.015100676 | 0.987951862 | 0.99897054 |
| 3.235837585 | 0.015077983 | 0.987969966 | 0.99897054 |
| 1.627812919 | 0.015073423 | 0.987973604 | 0.99897054 |
| 3.237269988 | -0.015063264 | 0.987981709 | 0.99897054 |
| 1.234199919 | 0.01506172 | 0.98798294 | 0.99897054 |
| 1.660674651 | -0.015057978 | 0.987985926 | 0.99897054 |
| 0.127863865 | -0.015053716 | 0.987989326 | 0.99897054 |
| 0.20582132 | -0.01504433 | 0.987996814 | 0.99897054 |
| 0.121192888 | 0.014990088 | 0.988040088 | 0.99897054 |
| 0.26038361 | -0.014987716 | 0.988041981 | 0.99897054 |
| 1.292396156 | -0.014943849 | 0.988076978 | 0.99897054 |
| 0.682086373 | -0.014926646 | 0.988090701 | 0.99897054 |
| 0.317721485 | 0.014876737 | 0.988130519 | 0.99897054 |
| 0.317721485 | 0.014876737 | 0.988130519 | 0.99897054 |
| 0.42036204 | 0.014867189 | 0.988138137 | 0.99897054 |
| 2.711327519 | -0.014776274 | 0.988210668 | 0.99897054 |
| 1.043459772 | 0.014762081 | 0.988221991 | 0.99897054 |
| 1.043459772 | 0.014762081 | 0.988221991 | 0.99897054 |
| 3.238048562 | -0.014716831 | 0.988258092 | 0.99897054 |
| 0.375977601 | -0.014695146 | 0.988275392 | 0.99897054 |
| 0.405309534 | 0.014615292 | 0.988339099 | 0.99897054 |
| 0.775396487 | 0.014598321 | 0.988352639 | 0.99897054 |
| 0.573863658 | 0.014591003 | 0.988358477 | 0.99897054 |
| 0.632867523 | -0.014563499 | 0.98838042 | 0.99897054 |
| 1.62231266 | -0.014557038 | 0.988385574 | 0.99897054 |
| 0.679787801 | 0.014555848 | 0.988386524 | 0.99897054 |

| | | | |
|---|---|---|---|
| 0.614827085 | 0.014541138 | 0.988398259 | 0.99897054 |
| 0.501637669 | 0.014522838 | 0.988412859 | 0.99897054 |
| 0.402603472 | 0.014479685 | 0.988447287 | 0.99897054 |
| 0.214433379 | 0.014479205 | 0.98844767 | 0.99897054 |
| 2.661185435 | 0.014456793 | 0.98846555 | 0.99897054 |
| 0.368247036 | -0.014443047 | 0.988476517 | 0.99897054 |
| 0.802624355 | -0.014439791 | 0.988479114 | 0.99897054 |
| 0.574544043 | -0.014340475 | 0.988558349 | 0.999004224 |
| 0.209896041 | 0.014327958 | 0.988568335 | 0.999004224 |
| 1.13684462 | -0.014305619 | 0.988586157 | 0.999004224 |
| 0.208730966 | 0.014251912 | 0.988629004 | 0.999013562 |
| 0.354896016 | 0.01423244 | 0.988644539 | 0.999013562 |
| 0.284821118 | -0.0141633 | 0.9886997 | 0.999044471 |
| 0.325599361 | -0.01410968 | 0.988742478 | 0.999062868 |
| 0.436437337 | 0.014077735 | 0.988767964 | 0.99906379 |
| 2.705404474 | -0.014010277 | 0.988821782 | 0.99909334 |
| 0.250101891 | -0.013932348 | 0.988883954 | 0.999131329 |
| 1.146666757 | 0.01385729 | 0.988943836 | 0.999167002 |
| 0.640962496 | 0.013803469 | 0.988986775 | 0.999185555 |
| 1.573040182 | 0.013751708 | 0.98902807 | 0.999202447 |
| 0.355104914 | -0.013647495 | 0.989111212 | 0.999212308 |
| 2.098481985 | -0.013642671 | 0.989115061 | 0.999212308 |
| 0.146853423 | 0.01362891 | 0.98912604 | 0.999212308 |
| 0.422820432 | -0.013614663 | 0.989137406 | 0.999212308 |
| 0.188096627 | 0.013585452 | 0.989160711 | 0.999212308 |
| 0.410589883 | 0.013498346 | 0.989230205 | 0.999231952 |
| 0.137457846 | 0.013460713 | 0.98926023 | 0.999231952 |
| 0.900782989 | -0.013452174 | 0.989267042 | 0.999231952 |
| 0.336523207 | -0.013437858 | 0.989278464 | 0.999231952 |
| 1.185748207 | 0.013395204 | 0.989312493 | 0.9992415 |
| 2.759745301 | 0.013320116 | 0.989372399 | 0.999277183 |
| 0.777496013 | -0.01326138 | 0.989419259 | 0.999299688 |
| 0.116264238 | -0.013186849 | 0.989478721 | 0.999308983 |
| 0.335154063 | -0.013145323 | 0.989511852 | 0.999308983 |
| 0.132612665 | -0.013109824 | 0.989540173 | 0.999308983 |
| 1.149722434 | -0.013036198 | 0.989598913 | 0.999308983 |
| 2.07761114 | -0.013003234 | 0.989625212 | 0.999308983 |
| 0.356645005 | -0.012940588 | 0.989675193 | 0.999308983 |
| 1.187300049 | -0.012924241 | 0.989688235 | 0.999308983 |
| 0.254642411 | -0.012902089 | 0.989705908 | 0.999308983 |
| 0.093917981 | 0.012900193 | 0.989707421 | 0.999308983 |
| 1.663327228 | -0.012894988 | 0.989711573 | 0.999308983 |
| 1.008724801 | 0.012887502 | 0.989717546 | 0.999308983 |
| 0.131633968 | -0.012712315 | 0.989857314 | 0.999308983 |
| 1.670046652 | -0.012654518 | 0.989903425 | 0.999308983 |

| | | | |
|---|---|---|---|
| 0.659521293 | 0.012637129 | 0.989917298 | 0.999308983 |
| 0.14081479 | -0.012618271 | 0.989932343 | 0.999308983 |
| 0.089450816 | -0.01259605 | 0.989950072 | 0.999308983 |
| 3.228747634 | -0.012570823 | 0.989970199 | 0.999308983 |
| 0.582459436 | 0.012536985 | 0.989997195 | 0.999308983 |
| 1.721135452 | 0.012525673 | 0.99000622 | 0.999308983 |
| 1.721135452 | 0.012525673 | 0.99000622 | 0.999308983 |
| 0.57698588 | 0.012507447 | 0.990020761 | 0.999308983 |
| 2.741637298 | 0.012503421 | 0.990023973 | 0.999308983 |
| 2.125276538 | -0.01240742 | 0.990100565 | 0.999308983 |
| 0.43840424 | -0.012390087 | 0.990114394 | 0.999308983 |
| 0.321177341 | 0.012372484 | 0.990128438 | 0.999308983 |
| 0.564598205 | -0.012372363 | 0.990128534 | 0.999308983 |
| 0.323723631 | 0.012329678 | 0.99016259 | 0.999308983 |
| 1.025212876 | -0.012324471 | 0.990166744 | 0.999308983 |
| 1.598574754 | 0.01232404 | 0.990167088 | 0.999308983 |
| 2.722498971 | 0.01230791 | 0.990179956 | 0.999308983 |
| 0.655076484 | -0.012251816 | 0.99022471 | 0.999308983 |
| 0.639638131 | 0.012244633 | 0.99023044 | 0.999308983 |
| 1.647620615 | -0.012233216 | 0.990239549 | 0.999308983 |
| 0.223213506 | 0.01215104 | 0.990305111 | 0.999310691 |
| 2.108312247 | -0.012146093 | 0.990309058 | 0.999310691 |
| 0.705541884 | -0.012115527 | 0.990333445 | 0.999310691 |
| 1.155728591 | 0.01206375 | 0.990374754 | 0.999310691 |
| 0.341107934 | -0.01200949 | 0.990418043 | 0.999310691 |
| 3.23340728 | -0.011935858 | 0.99047679 | 0.999310691 |
| 0.208516407 | 0.011913401 | 0.990494706 | 0.999310691 |
| 0.232661796 | 0.011903213 | 0.990502834 | 0.999310691 |
| 1.645376228 | -0.011844358 | 0.990549791 | 0.999310691 |
| 1.102219696 | 0.011810467 | 0.99057683 | 0.999310691 |
| 1.192374058 | -0.011809302 | 0.990577759 | 0.999310691 |
| 3.237511295 | -0.011782032 | 0.990599516 | 0.999310691 |
| 0.417627796 | 0.011780267 | 0.990600924 | 0.999310691 |
| 2.066119418 | 0.011741172 | 0.990632115 | 0.999310691 |
| 2.107813867 | 0.011735007 | 0.990637034 | 0.999310691 |
| 0.09047803 | 0.01167507 | 0.990684853 | 0.999310691 |
| 0.190831711 | 0.011674314 | 0.990685456 | 0.999310691 |
| 3.231211547 | -0.011645758 | 0.990708239 | 0.999310691 |
| 1.596862385 | 0.011637622 | 0.990714731 | 0.999310691 |
| 1.645225665 | -0.011557145 | 0.990778938 | 0.999310691 |
| 0.555296867 | -0.011529196 | 0.990801237 | 0.999310691 |
| 0.154587286 | -0.011525466 | 0.990804212 | 0.999310691 |
| 1.60703739 | -0.01152254 | 0.990806546 | 0.999310691 |
| 2.731530363 | 0.011370087 | 0.990928179 | 0.999331975 |
| 0.15395359 | 0.011355993 | 0.990939423 | 0.999331975 |

| | | | |
| --- | --- | --- | --- |
| 1.616049539 | 0.011336089 | 0.990955304 | 0.999331975 |
| 0.100957596 | 0.011330121 | 0.990960065 | 0.999331975 |
| 0.311874949 | -0.011298115 | 0.9909856 | 0.999331975 |
| 2.75259345 | 0.011202727 | 0.991061704 | 0.999331975 |
| 0.780770367 | 0.011190639 | 0.991071348 | 0.999331975 |
| 1.288316012 | 0.011186506 | 0.991074646 | 0.999331975 |
| 0.282634793 | -0.011148297 | 0.99110513 | 0.999331975 |
| 0.073548102 | 0.011020374 | 0.991207192 | 0.999331975 |
| 0.732536394 | -0.010986736 | 0.991234029 | 0.999331975 |
| 3.230525276 | 0.010972359 | 0.9912455 | 0.999331975 |
| 0.599115965 | 0.010968765 | 0.991248367 | 0.999331975 |
| 1.080998121 | -0.010965174 | 0.991251232 | 0.999331975 |
| 0.524323718 | -0.010963518 | 0.991252553 | 0.999331975 |
| 2.059007469 | -0.010914456 | 0.991291697 | 0.999331975 |
| 0.362859381 | 0.010905168 | 0.991299107 | 0.999331975 |
| 0.221999231 | -0.01086903 | 0.99132794 | 0.999331975 |
| 2.732869679 | -0.010820897 | 0.991366342 | 0.999331975 |
| 1.626264301 | -0.010794344 | 0.991387527 | 0.999331975 |
| 2.809381547 | -0.010611959 | 0.991533041 | 0.999331975 |
| 3.231566575 | -0.010527569 | 0.99160037 | 0.999331975 |
| 2.795994479 | 0.010473717 | 0.991643336 | 0.999331975 |
| 0.52534247 | 0.010454659 | 0.991658541 | 0.999331975 |
| 0.52534247 | 0.010454659 | 0.991658541 | 0.999331975 |
| 0.52534247 | 0.010454659 | 0.991658541 | 0.999331975 |
| 0.52534247 | 0.010454659 | 0.991658541 | 0.999331975 |
| 0.147561132 | 0.010416659 | 0.991688859 | 0.999331975 |
| 0.165075736 | -0.010388636 | 0.991711217 | 0.999331975 |
| 0.161253864 | -0.010384677 | 0.991714375 | 0.999331975 |
| 0.617000693 | 0.010321536 | 0.991764752 | 0.999331975 |
| 3.228401102 | 0.010312103 | 0.991772278 | 0.999331975 |
| 0.147337816 | -0.010294339 | 0.991786451 | 0.999331975 |
| 1.629335329 | -0.010280362 | 0.991797602 | 0.999331975 |
| 2.736676633 | -0.010263876 | 0.991810756 | 0.999331975 |
| 0.634204987 | -0.010233045 | 0.991835354 | 0.999331975 |
| 1.607643806 | -0.010207382 | 0.991855829 | 0.999331975 |
| 0.683862846 | -0.010124869 | 0.991921662 | 0.999331975 |
| 0.566656658 | 0.010112159 | 0.991931802 | 0.999331975 |
| 1.082135603 | 0.010104444 | 0.991937957 | 0.999331975 |
| 1.195154481 | -0.01009754 | 0.991943466 | 0.999331975 |
| 0.255951238 | 0.010082838 | 0.991955196 | 0.999331975 |
| 2.084054358 | 0.009972441 | 0.992043275 | 0.999331975 |
| 0.357870232 | 0.009932545 | 0.992075106 | 0.999331975 |
| 0.357870232 | 0.009932545 | 0.992075106 | 0.999331975 |
| 2.779021021 | -0.009916444 | 0.992087952 | 0.999331975 |
| 1.34684387 | -0.009867748 | 0.992126804 | 0.999331975 |

| | | | |
|---|---|---|---|
| 1.60185662 | 0.009859221 | 0.992133608 | 0.999331975 |
| 0.402366997 | -0.009842572 | 0.99214689 | 0.999331975 |
| 2.681041175 | 0.009818954 | 0.992165734 | 0.999331975 |
| 3.236378216 | -0.009794937 | 0.992184896 | 0.999331975 |
| 0.263007897 | 0.009793029 | 0.992186418 | 0.999331975 |
| 0.439472113 | 0.009774925 | 0.992200863 | 0.999331975 |
| 0.506026627 | -0.009702808 | 0.992258401 | 0.999331975 |
| 0.174541341 | -0.009688112 | 0.992270126 | 0.999331975 |
| 0.441454661 | -0.00967007 | 0.992284521 | 0.999331975 |
| 1.110872019 | 0.009666653 | 0.992287247 | 0.999331975 |
| 0.824982074 | 0.009574091 | 0.992361097 | 0.999331975 |
| 0.214117563 | -0.009565353 | 0.992368069 | 0.999331975 |
| 0.365025711 | 0.009553565 | 0.992377474 | 0.999331975 |
| 1.632564222 | 0.00953026 | 0.992396068 | 0.999331975 |
| 0.569796451 | -0.009491162 | 0.992427262 | 0.999331975 |
| 1.14221955 | 0.009456316 | 0.992455064 | 0.999331975 |
| 0.372177947 | 0.009450292 | 0.99245987 | 0.999331975 |
| 0.345051953 | 0.009439669 | 0.992468346 | 0.999331975 |
| 2.152934487 | 0.009405238 | 0.992495817 | 0.999331975 |
| 1.069604928 | -0.009394506 | 0.992504379 | 0.999331975 |
| 1.261974651 | 0.009387395 | 0.992510053 | 0.999331975 |
| 0.614436681 | -0.009370416 | 0.992523599 | 0.999331975 |
| 1.553396709 | 0.009308338 | 0.992573128 | 0.999332556 |
| 2.192748192 | -0.009308081 | 0.992573333 | 0.999332556 |
| 0.534041817 | 0.009256855 | 0.992614204 | 0.999348957 |
| 0.639352424 | 0.009171037 | 0.992682674 | 0.999393145 |
| 2.123697342 | -0.009109586 | 0.992731702 | 0.999400786 |
| 2.755179597 | 0.009063322 | 0.992768614 | 0.999400786 |
| 0.105451352 | 0.009037045 | 0.99278958 | 0.999400786 |
| 0.656283674 | -0.008966425 | 0.992845924 | 0.999400786 |
| 3.229891453 | 0.008954163 | 0.992855707 | 0.999400786 |
| 0.091236844 | -0.008950392 | 0.992858716 | 0.999400786 |
| 2.707159803 | -0.008941153 | 0.992866087 | 0.999400786 |
| 1.230912338 | -0.008902729 | 0.992896744 | 0.999400786 |
| 0.557510598 | 0.008884247 | 0.99291149 | 0.999400786 |
| 1.62177462 | 0.008796888 | 0.99298119 | 0.999446199 |
| 1.233554687 | 0.008686766 | 0.99306905 | 0.999509888 |
| 0.211171844 | 0.008550785 | 0.993177544 | 0.999559073 |
| 0.347037427 | 0.008497346 | 0.993220181 | 0.999559073 |
| 1.633829136 | 0.008468923 | 0.993242858 | 0.999559073 |
| 2.6808796 | 0.00840635 | 0.993292782 | 0.999559073 |
| 2.096297967 | 0.008384369 | 0.99331032 | 0.999559073 |
| 0.196373977 | -0.008317954 | 0.993363309 | 0.999559073 |
| 1.598308464 | 0.008278496 | 0.993394791 | 0.999559073 |
| 3.228350752 | 0.008258775 | 0.993410526 | 0.999559073 |

| | | | |
|---|---|---|---|
| 0.165791186 | -0.008130824 | 0.993512613 | 0.999559073 |
| 0.592596459 | 0.008077503 | 0.993555155 | 0.999559073 |
| 0.384098723 | 0.008042444 | 0.993583127 | 0.999559073 |
| 0.983006316 | 0.008001933 | 0.99361545 | 0.999559073 |
| 1.269765357 | -0.007974249 | 0.993637537 | 0.999559073 |
| 0.610387258 | -0.007947378 | 0.993658977 | 0.999559073 |
| 0.205206937 | 0.007930947 | 0.993672086 | 0.999559073 |
| 3.233415474 | 0.007918755 | 0.993681813 | 0.999559073 |
| 2.104874471 | 0.007907363 | 0.993690903 | 0.999559073 |
| 0.371513428 | 0.007832854 | 0.993750351 | 0.999559073 |
| 0.127945279 | -0.007827499 | 0.993754623 | 0.999559073 |
| 1.182713334 | -0.00779392 | 0.993781414 | 0.999559073 |
| 2.053683991 | -0.007779488 | 0.99379293 | 0.999559073 |
| 2.934091049 | -0.007738286 | 0.993825802 | 0.999559073 |
| 0.645687925 | -0.00771207 | 0.99384672 | 0.999559073 |
| 0.178500303 | 0.007708818 | 0.993849314 | 0.999559073 |
| 0.487319879 | 0.007671351 | 0.993879207 | 0.999559073 |
| 0.270933331 | -0.007638574 | 0.993905359 | 0.999559073 |
| 0.118602378 | 0.007579912 | 0.993952163 | 0.999559073 |
| 0.210934533 | -0.007471115 | 0.994038968 | 0.999559073 |
| 1.720269495 | -0.007469633 | 0.994040151 | 0.999559073 |
| 0.083184687 | 0.007449902 | 0.994055893 | 0.999559073 |
| 0.31133931 | 0.007424947 | 0.994075804 | 0.999559073 |
| 0.443154616 | -0.00742472 | 0.994075985 | 0.999559073 |
| 0.341941773 | -0.007418781 | 0.994080724 | 0.999559073 |
| 0.593308562 | 0.007389347 | 0.994104207 | 0.999559073 |
| 0.376783656 | 0.00726453 | 0.994203794 | 0.999559073 |
| 1.113898922 | -0.007240742 | 0.994222774 | 0.999559073 |
| 1.377511726 | 0.007240124 | 0.994223268 | 0.999559073 |
| 0.182319266 | -0.00715447 | 0.994291608 | 0.999559073 |
| 0.664001047 | 0.007149749 | 0.994295374 | 0.999559073 |
| 0.709985827 | 0.007145906 | 0.994298441 | 0.999559073 |
| 2.71691712 | 0.007118469 | 0.994320331 | 0.999559073 |
| 0.076649557 | 0.007044842 | 0.994379076 | 0.999559073 |
| 0.130330323 | -0.006974601 | 0.994435118 | 0.999559073 |
| 1.403767038 | 0.006960152 | 0.994446647 | 0.999559073 |
| 0.564375511 | -0.006946575 | 0.99445748 | 0.999559073 |
| 1.675741753 | 0.006943564 | 0.994459882 | 0.999559073 |
| 2.702546471 | 0.006916826 | 0.994481215 | 0.999559073 |
| 0.382928601 | -0.006885809 | 0.994505963 | 0.999559073 |
| 0.152084137 | -0.006863012 | 0.994524151 | 0.999559073 |
| 0.124129044 | -0.006861672 | 0.994525221 | 0.999559073 |
| 1.648586354 | -0.00685911 | 0.994527265 | 0.999559073 |
| 3.232170349 | -0.006808603 | 0.994567562 | 0.999559073 |
| 2.123767555 | -0.006795892 | 0.994577705 | 0.999559073 |

| | | | |
|---|---|---|---|
| 1.174987848 | 0.006781358 | 0.994589301 | 0.999559073 |
| 0.305245224 | 0.006780053 | 0.994590342 | 0.999559073 |
| 0.342643137 | 0.006743346 | 0.994619629 | 0.999559073 |
| 0.56397991 | -0.006735061 | 0.99462624 | 0.999559073 |
| 0.669223791 | 0.006703763 | 0.994651211 | 0.999559073 |
| 0.342894905 | -0.006672994 | 0.994675761 | 0.999559073 |
| 0.250085011 | -0.006668314 | 0.994679494 | 0.999559073 |
| 0.164025423 | -0.006666296 | 0.994681105 | 0.999559073 |
| 0.841723936 | -0.006648952 | 0.994694943 | 0.999559073 |
| 0.163312438 | 0.006632307 | 0.994708224 | 0.999559073 |
| 1.594768498 | -0.006602261 | 0.994732196 | 0.999559073 |
| 0.078170702 | -0.006584089 | 0.994746695 | 0.999559073 |
| 1.131573084 | 0.006571205 | 0.994756975 | 0.999559073 |
| 1.600418056 | 0.006520313 | 0.99479758 | 0.999559073 |
| 0.440433203 | -0.006515248 | 0.994801621 | 0.999559073 |
| 0.148681333 | -0.006488562 | 0.994822913 | 0.999559073 |
| 0.59105297 | -0.006468603 | 0.994838837 | 0.999559073 |
| 0.120101397 | 0.006330319 | 0.99494917 | 0.999635972 |
| 0.30283701 | 0.006310903 | 0.994964661 | 0.999635972 |
| 0.243376332 | 0.006237014 | 0.995023615 | 0.999635972 |
| 0.214188907 | -0.006213618 | 0.995042282 | 0.999635972 |
| 2.691252849 | 0.006190123 | 0.995061028 | 0.999635972 |
| 3.230063455 | -0.006162722 | 0.995082891 | 0.999635972 |
| 0.412374086 | 0.006147393 | 0.995095121 | 0.999635972 |
| 1.092453628 | -0.006122298 | 0.995115144 | 0.999635972 |
| 1.598683712 | 0.006085548 | 0.995144465 | 0.999635972 |
| 0.264361146 | -0.006064526 | 0.995161238 | 0.999635972 |
| 0.529089009 | 0.005986171 | 0.995223755 | 0.999640347 |
| 2.749655972 | -0.005979275 | 0.995229257 | 0.999640347 |
| 0.791490021 | 0.005961162 | 0.995243709 | 0.999640347 |
| 2.715656901 | -0.005926618 | 0.995271271 | 0.999640347 |
| 0.179081456 | -0.005876125 | 0.995311558 | 0.999640347 |
| 0.110908511 | -0.005874176 | 0.995313113 | 0.999640347 |
| 2.616117502 | 0.005642719 | 0.995497786 | 0.999772146 |
| 0.147375683 | 0.00562677 | 0.995510511 | 0.999772146 |
| 1.592809013 | 0.005491686 | 0.995618291 | 0.999772146 |
| 1.570430065 | -0.005443958 | 0.995656371 | 0.999772146 |
| 2.124194323 | -0.00543384 | 0.995664444 | 0.999772146 |
| 0.62770254 | -0.00534302 | 0.995736907 | 0.999772146 |
| 2.723765135 | 0.005326348 | 0.995750209 | 0.999772146 |
| 1.182905346 | 0.005311521 | 0.99576204 | 0.999772146 |
| 2.676055321 | 0.005303179 | 0.995768695 | 0.999772146 |
| 0.095433366 | 0.005279558 | 0.995787542 | 0.999772146 |
| 0.380925916 | -0.005241743 | 0.995817714 | 0.999772146 |
| 0.150353557 | -0.005210391 | 0.995842728 | 0.999772146 |

| | | | |
|---|---|---|---|
| 1.163532591 | 0.005207733 | 0.995844849 | 0.999772146 |
| 3.232001628 | -0.005189668 | 0.995859262 | 0.999772146 |
| 0.516394824 | 0.00518317 | 0.995864447 | 0.999772146 |
| 2.357720898 | -0.005175267 | 0.995870753 | 0.999772146 |
| 0.162250244 | 0.005170942 | 0.995874204 | 0.999772146 |
| 2.097285758 | -0.005154957 | 0.995886958 | 0.999772146 |
| 0.231447307 | -0.005095086 | 0.995934727 | 0.999779407 |
| 3.227300439 | 0.005084253 | 0.99594337 | 0.999779407 |
| 1.996620441 | -0.004971573 | 0.996033275 | 0.999842346 |
| 1.167985182 | -0.00494403 | 0.996055251 | 0.999842346 |
| 0.861226395 | -0.00491165 | 0.996081086 | 0.999843594 |
| 0.205884053 | 0.00484837 | 0.996131576 | 0.999846904 |
| 3.229804095 | -0.004786765 | 0.996180729 | 0.999846904 |
| 2.183830713 | -0.004768023 | 0.996195683 | 0.999846904 |
| 0.372810875 | 0.004741109 | 0.996217157 | 0.999846904 |
| 0.3279841 | -0.004674129 | 0.996270598 | 0.999846904 |
| 0.674405383 | -0.004617236 | 0.996315992 | 0.999846904 |
| 3.233364113 | -0.004612677 | 0.996319629 | 0.999846904 |
| 1.230763629 | 0.004594263 | 0.996334321 | 0.999846904 |
| 2.697009494 | 0.004582333 | 0.99634384 | 0.999846904 |
| 2.73077404 | -0.004554308 | 0.996366201 | 0.999846904 |
| 0.433006107 | -0.004538259 | 0.996379005 | 0.999846904 |
| 0.203066725 | 0.004537661 | 0.996379483 | 0.999846904 |
| 0.647041167 | 0.004495197 | 0.996413363 | 0.999856225 |
| 2.714508782 | 0.004419297 | 0.996473923 | 0.999865255 |
| 0.562895931 | 0.004402838 | 0.996487055 | 0.999865255 |
| 1.631519996 | 0.004391454 | 0.996496138 | 0.999865255 |
| 0.286148404 | -0.004289258 | 0.996577678 | 0.999882061 |
| 1.269509198 | -0.004202665 | 0.996646769 | 0.999882061 |
| 0.071452334 | -0.004194914 | 0.996652953 | 0.999882061 |
| 0.119610626 | 0.004176545 | 0.996667609 | 0.999882061 |
| 2.712956626 | 0.004072095 | 0.996750948 | 0.999882061 |
| 3.235407674 | 0.004062323 | 0.996758744 | 0.999882061 |
| 0.353313976 | 0.003992744 | 0.996814259 | 0.999882061 |
| 1.61668973 | -0.003859897 | 0.996920255 | 0.999882061 |
| 3.232589564 | -0.00385868 | 0.996921227 | 0.999882061 |
| 1.153785586 | 0.003788454 | 0.996977258 | 0.999882061 |
| 0.632725697 | -0.003781562 | 0.996982757 | 0.999882061 |
| 2.172358459 | -0.003749145 | 0.997008622 | 0.999882061 |
| 0.341426547 | 0.003748354 | 0.997009254 | 0.999882061 |
| 3.237122464 | 0.003740575 | 0.99701546 | 0.999882061 |
| 2.648829659 | 0.003717167 | 0.997034137 | 0.999882061 |
| 0.087928953 | 0.003705151 | 0.997043724 | 0.999882061 |
| 2.065456296 | -0.003684752 | 0.99706 | 0.999882061 |
| 2.161671273 | 0.003651563 | 0.997086481 | 0.999882061 |

| | | | |
|---|---|---|---|
| 2.115224028 | -0.003639647 | 0.997095988 | 0.999882061 |
| 0.692441785 | 0.003546459 | 0.997170341 | 0.999882061 |
| 0.354852832 | -0.00351182 | 0.997197979 | 0.999882061 |
| 0.521833379 | -0.003454464 | 0.997243742 | 0.999882061 |
| 0.106222862 | -0.003417188 | 0.997273484 | 0.999882061 |
| 0.281248605 | -0.003411379 | 0.997278119 | 0.999882061 |
| 2.182073065 | 0.003333133 | 0.997340549 | 0.999882061 |
| 0.706430429 | 0.003314521 | 0.9973554 | 0.999882061 |
| 0.16943617 | -0.003245624 | 0.997410371 | 0.999882061 |
| 0.376305181 | 0.00324095 | 0.997414101 | 0.999882061 |
| 3.233959243 | 0.003211725 | 0.997437419 | 0.999882061 |
| 0.337903825 | 0.003118371 | 0.997511904 | 0.999882061 |
| 0.422278169 | 0.003091306 | 0.997533498 | 0.999882061 |
| 0.61770928 | -0.003075015 | 0.997546497 | 0.999882061 |
| 0.550271925 | -0.003047572 | 0.997568393 | 0.999882061 |
| 2.091212082 | 0.0030423 | 0.9975726 | 0.999882061 |
| 3.229818061 | 0.002983214 | 0.997619744 | 0.999882061 |
| 1.262216961 | -0.002970674 | 0.997629749 | 0.999882061 |
| 0.761199682 | -0.002942507 | 0.997652223 | 0.999882061 |
| 0.758246532 | 0.002904986 | 0.99768216 | 0.999882061 |
| 0.631874796 | -0.002898223 | 0.997687556 | 0.999882061 |
| 0.348534578 | -0.002889684 | 0.997694369 | 0.999882061 |
| 0.396917503 | 0.002833703 | 0.997739035 | 0.999882061 |
| 0.568381393 | 0.002819104 | 0.997750683 | 0.999882061 |
| 2.706640063 | -0.002790978 | 0.997773124 | 0.999882061 |
| 1.605441516 | -0.002766823 | 0.997792398 | 0.999882061 |
| 0.658527003 | -0.002731988 | 0.997820192 | 0.999882061 |
| 0.323148029 | -0.002720055 | 0.997829713 | 0.999882061 |
| 0.876087579 | 0.002706949 | 0.99784017 | 0.999882061 |
| 1.55187874 | -0.002696809 | 0.99784826 | 0.999882061 |
| 1.717169635 | 0.002688083 | 0.997855222 | 0.999882061 |
| 0.130222316 | -0.002654695 | 0.997881863 | 0.999882061 |
| 0.466382034 | -0.002605797 | 0.997920877 | 0.999882061 |
| 1.283091178 | 0.002591053 | 0.997932641 | 0.999882061 |
| 0.240918644 | -0.002576422 | 0.997944315 | 0.999882061 |
| 2.71541133 | 0.002506507 | 0.998000099 | 0.999882061 |
| 1.650503866 | 0.002403084 | 0.998082618 | 0.999882061 |
| 1.557379495 | -0.002395612 | 0.99808858 | 0.999882061 |
| 0.123002559 | 0.002373208 | 0.998106455 | 0.999882061 |
| 0.601794649 | -0.002372463 | 0.99810705 | 0.999882061 |
| 0.205206716 | 0.002361727 | 0.998115616 | 0.999882061 |
| 0.287512649 | -0.00233337 | 0.998138241 | 0.999882061 |
| 0.346992708 | 0.002300444 | 0.998164513 | 0.999882061 |
| 0.18455243 | -0.002279413 | 0.998181293 | 0.999882061 |
| 0.37995887 | 0.002271597 | 0.998187529 | 0.999882061 |

| | | | |
|---|---|---|---|
| 0.151830294 | 0.002222301 | 0.998226862 | 0.999882061 |
| 0.298938202 | 0.002221115 | 0.998227808 | 0.999882061 |
| 0.23586642 | 0.002201301 | 0.998243617 | 0.999882061 |
| 3.232063925 | -0.002102841 | 0.998322177 | 0.999882061 |
| 0.241669382 | 0.00209692 | 0.998326901 | 0.999882061 |
| 0.613276501 | 0.002094998 | 0.998328435 | 0.999882061 |
| 1.022139192 | -0.002056993 | 0.998358759 | 0.999882061 |
| 0.219923177 | 0.002056129 | 0.998359448 | 0.999882061 |
| 1.613574616 | 0.002055465 | 0.998359977 | 0.999882061 |
| 1.067416561 | -0.002045764 | 0.998367717 | 0.999882061 |
| 2.679783695 | -0.0019965 | 0.998407025 | 0.999882061 |
| 0.272929114 | -0.001970656 | 0.998427645 | 0.999882061 |
| 3.227744032 | -0.001964775 | 0.998432337 | 0.999882061 |
| 1.595221421 | 0.001916624 | 0.998470756 | 0.999882061 |
| 0.215849421 | 0.001916054 | 0.998471211 | 0.999882061 |
| 2.692047993 | -0.001884335 | 0.998496519 | 0.999882061 |
| 1.651789476 | -0.001874375 | 0.998504466 | 0.999882061 |
| 0.740756587 | 0.001873855 | 0.998504881 | 0.999882061 |
| 0.438932509 | -0.00182461 | 0.998544172 | 0.999887111 |
| 1.179654083 | 0.00180589 | 0.998559109 | 0.999887111 |
| 0.478118976 | 0.001750375 | 0.998603404 | 0.999906839 |
| 0.224683659 | -0.001699556 | 0.998643951 | 0.999922813 |
| 0.247865322 | 0.001564512 | 0.998751701 | 0.999952913 |
| 0.199277381 | -0.001491296 | 0.998810118 | 0.999952913 |
| 0.105945703 | 0.001481894 | 0.99881762 | 0.999952913 |
| 2.712913854 | 0.001451436 | 0.998841922 | 0.999952913 |
| 0.361114438 | -0.001383837 | 0.998895858 | 0.999952913 |
| 3.235001263 | 0.001382528 | 0.998896903 | 0.999952913 |
| 0.220626675 | -0.001350762 | 0.998922248 | 0.999952913 |
| 0.520848973 | -0.001347954 | 0.998924489 | 0.999952913 |
| 0.372169117 | -0.0013208 | 0.998946155 | 0.999952913 |
| 2.721034293 | -0.001299733 | 0.998962964 | 0.999952913 |
| 2.691341592 | -0.001268379 | 0.99898798 | 0.999952913 |
| 0.284272417 | -0.001221412 | 0.999025454 | 0.999952913 |
| 0.524465303 | -0.001189824 | 0.999050658 | 0.999952913 |
| 0.355082588 | 0.001161621 | 0.999073161 | 0.999952913 |
| 0.404166439 | -0.001140112 | 0.999090323 | 0.999952913 |
| 1.17958593 | -0.001134028 | 0.999095177 | 0.999952913 |
| 0.490356386 | -0.001075553 | 0.999141833 | 0.999952913 |
| 0.629767259 | -0.001042217 | 0.999168432 | 0.999952913 |
| 0.211983721 | -0.001012247 | 0.999192344 | 0.999952913 |
| 2.773460961 | 0.000961071 | 0.999233177 | 0.999952913 |
| 0.458373565 | 0.000857911 | 0.999315486 | 0.999952913 |
| 0.65731222 | 0.000786132 | 0.999372757 | 0.999952913 |
| 1.116639775 | -0.000772647 | 0.999383517 | 0.999952913 |

| | | | |
|---|---|---|---|
| 2.09901575 | 0.000737284 | 0.999411732 | 0.999952913 |
| 1.126711382 | 0.000699597 | 0.999441802 | 0.999952913 |
| 1.587999987 | -0.000679025 | 0.999458217 | 0.999952913 |
| 2.70435029 | 0.000613591 | 0.999510426 | 0.999952913 |
| 2.138814055 | 0.000606748 | 0.999515885 | 0.999952913 |
| 0.196949288 | -0.00054817 | 0.999562623 | 0.999952913 |
| 0.106068799 | 0.000532088 | 0.999575455 | 0.999952913 |
| 2.71895001 | 0.000494617 | 0.999605353 | 0.999952913 |
| 0.904885155 | -0.000481904 | 0.999615496 | 0.999952913 |
| 1.201621536 | -0.000449416 | 0.999641418 | 0.999952913 |
| 1.072251584 | -0.000443984 | 0.999645752 | 0.999952913 |
| 2.112521512 | -0.000428372 | 0.999658208 | 0.999952913 |
| 0.238689575 | -0.000409987 | 0.999672878 | 0.999952913 |
| 2.80210557 | 0.000361578 | 0.999711502 | 0.999952913 |
| 0.465785377 | -0.000350197 | 0.999720584 | 0.999952913 |
| 0.546339461 | 0.000346036 | 0.999723903 | 0.999952913 |
| 3.234463859 | 0.00034263 | 0.99972662 | 0.999952913 |
| 0.768168785 | -0.000335352 | 0.999732428 | 0.999952913 |
| 2.202571045 | 0.000284155 | 0.999773277 | 0.999952913 |
| 3.22970235 | 0.000279979 | 0.999776609 | 0.999952913 |
| 0.556615416 | -0.000275212 | 0.999780412 | 0.999952913 |
| 0.096668732 | -0.000274785 | 0.999780753 | 0.999952913 |
| 2.136790606 | 0.000176109 | 0.999859485 | 0.999953323 |
| 0.072060197 | -0.000143907 | 0.999885179 | 0.999953323 |
| 0.332547309 | -0.000139821 | 0.999888439 | 0.999953323 |
| 2.805301069 | -0.000124424 | 0.999900724 | 0.999953323 |
| 1.564112388 | 0.00012015 | 0.999904134 | 0.999953323 |
| 3.234677703 | 7.39E-05 | 0.999941062 | 0.999965657 |
| 1.120079052 | -1.55E-05 | 0.999987604 | 0.999987604 |
| 3.234962534 | 0.035578684 | NA | 1 |
| 2.805802623 | 1.845867956 | NA | 1 |
| 3.234770669 | 0.368760111 | NA | 1 |
| 3.235546816 | 0.435611507 | NA | 1 |
| 3.228080134 | -0.045797818 | NA | 1 |
| 3.241764577 | 0.145612311 | NA | 1 |
| 3.235378287 | 0.294107016 | NA | 1 |
| 1.721308835 | -0.093839388 | NA | 1 |
| 2.03041101 | -0.546386721 | NA | 1 |
| 3.232412701 | -0.189368629 | NA | 1 |
| 3.233538107 | 0.112958956 | NA | 1 |
| 3.231414011 | 0.024081363 | NA | 1 |
| 1.147268435 | -1.104727087 | NA | 1 |
| 3.239122446 | 0.019942544 | NA | 1 |
| 3.231959566 | 0.294291097 | NA | 1 |
| 1.316034724 | 0.070162253 | NA | 1 |

| | | | |
|---|---|---|---|
| 3.235610961 | -0.324334644 | NA | 1 |
| 2.169393008 | 0.516982789 | NA | 1 |
| 3.237255864 | 0.242100279 | NA | 1 |
| 3.227313021 | -0.28528823 | NA | 1 |
| 3.245859454 | 0.020000131 | NA | 1 |
| 3.240205035 | -0.257245781 | NA | 1 |
| 3.245307982 | 0.02002219 | NA | 1 |
| 3.242308035 | -0.040795954 | NA | 1 |
| 3.245840896 | 0.003388248 | NA | 1 |
| 3.232655425 | 0.004881982 | NA | 1 |
| 3.23758587 | -0.554318972 | NA | 1 |
| 3.233587905 | 0.380598504 | NA | 1 |
| 2.02785235 | -0.807680086 | NA | 1 |
| 3.236007785 | -0.035480481 | NA | 1 |
| 1.193243816 | -0.472022803 | NA | 1 |
| 3.23467088 | 0.227895645 | NA | 1 |
| 3.244715017 | -0.031034474 | NA | 1 |
| 3.233682135 | -0.112001762 | NA | 1 |
| 3.242886529 | 0.00440153 | NA | 1 |
| 3.240538755 | 0.229172546 | NA | 1 |
| 3.242625587 | 0.145011633 | NA | 1 |
| 2.845893794 | -0.213566647 | NA | 1 |
| 3.235855721 | 0.012401213 | NA | 1 |
| 3.227886551 | 0.441773693 | NA | 1 |
| 2.650074773 | -0.504026902 | NA | 1 |
| 3.231956144 | 0.02055647 | NA | 1 |
| 1.562151441 | 0.796974678 | NA | 1 |
| 3.228326101 | -0.324266911 | NA | 1 |
| 1.00169729 | -1.460720205 | NA | 1 |
| 3.233891773 | 0.106068188 | NA | 1 |
| 3.229413806 | -0.879252971 | NA | 1 |
| 3.242061935 | -0.04817588 | NA | 1 |
| 3.229662303 | -0.270710584 | NA | 1 |
| 2.272456593 | 1.516899364 | NA | 1 |
| 3.229015219 | 1.068149212 | NA | 1 |
| 3.232169367 | -0.39967059 | NA | 1 |
| 2.010288814 | 0.666468969 | NA | 1 |
| 3.241517528 | 0.127806614 | NA | 1 |
| 3.231974724 | -0.67500185 | NA | 1 |
| 3.237776449 | -0.252136258 | NA | 1 |
| 2.662316171 | -0.289762014 | NA | 1 |
| 3.229732275 | 0.075324651 | NA | 1 |
| 3.229635913 | 0.115660366 | NA | 1 |
| 3.233476095 | 0.55901265 | NA | 1 |
| 3.232326996 | -0.293093922 | NA | 1 |

| | | | |
|---:|---:|:---|---:|
| 1.874317343 | -1.69177326 | NA | 1 |
| 3.238680131 | 0.016525157 | NA | 1 |
| 3.242784971 | -0.092286581 | NA | 1 |
| 3.240554957 | -0.053678077 | NA | 1 |
| 3.23874895 | 0.482645332 | NA | 1 |
| 3.236784236 | -0.136753713 | NA | 1 |
| 3.234352886 | -0.104558449 | NA | 1 |
| 3.232160387 | 0.563054938 | NA | 1 |
| 3.235181101 | -0.347536344 | NA | 1 |
| 3.229809358 | -0.025316819 | NA | 1 |
| 3.233771795 | 0.344187724 | NA | 1 |
| 1.212411284 | 0.820170898 | NA | 1 |
| 3.235007359 | -0.493935198 | NA | 1 |
| 3.231862608 | -0.383694241 | NA | 1 |
| 3.235646545 | -0.347303 | NA | 1 |
| 3.241021025 | 0.228179322 | NA | 1 |
| 3.235646545 | -0.347303 | NA | 1 |
| 3.23436541 | -0.211683121 | NA | 1 |
| 3.237984791 | 0.036127955 | NA | 1 |
| 3.238634865 | -0.246645509 | NA | 1 |
| 3.234718071 | -0.005347129 | NA | 1 |
| 3.235646545 | -0.347303 | NA | 1 |
| 3.230306537 | -0.269033921 | NA | 1 |
| 3.237984791 | 0.036127955 | NA | 1 |
| 2.161390724 | 0.202328399 | NA | 1 |
| 3.234448906 | -0.17501541 | NA | 1 |
| 3.238332055 | 0.080908412 | NA | 1 |
| 3.232956256 | -0.122456674 | NA | 1 |
| 3.238929367 | -0.485941954 | NA | 1 |
| 1.666021181 | -3.222910848 | NA | 1 |
| 3.236753337 | 0.574040125 | NA | 1 |
| 3.235653926 | -0.478263602 | NA | 1 |
| 3.235181101 | -0.347536344 | NA | 1 |
| 3.235181101 | -0.347536344 | NA | 1 |
| 3.244717949 | -0.107952235 | NA | 1 |
| 3.226291838 | -0.22399993 | NA | 1 |
| 3.237984791 | 0.036127955 | NA | 1 |
| 3.234718071 | -0.005347129 | NA | 1 |
| 0.990369494 | 0.50045076 | NA | 1 |
| 3.230306537 | -0.269033921 | NA | 1 |
| 3.230306537 | -0.269033921 | NA | 1 |
| 2.530224152 | -0.20116451 | NA | 1 |
| 1.487437374 | -0.001106514 | NA | 1 |
| 1.918981094 | -2.229865802 | NA | 1 |
| 3.228839427 | 0.060972312 | NA | 1 |

| | | | |
|---|---|---|---|
| 3.236340651 | 0.311752365 | NA | 1 |
| 3.229374835 | -0.084467128 | NA | 1 |
| 1.181716678 | -0.859641139 | NA | 1 |
| 3.24124691 | -0.128877797 | NA | 1 |
| 3.233525144 | -0.017215318 | NA | 1 |
| 3.229165921 | 0.141026632 | NA | 1 |
| 3.228544324 | 0.193244131 | NA | 1 |
| 3.244717949 | -0.107952235 | NA | 1 |
| 2.011562811 | 0.92276783 | NA | 1 |
| 3.229728314 | -0.849594539 | NA | 1 |
| 1.271043498 | -2.227594279 | NA | 1 |
| 0.819451093 | -0.874060738 | NA | 1 |
| 3.234689226 | -0.1152524 | NA | 1 |
| 3.234951849 | -0.308462627 | NA | 1 |
| 3.239722583 | 0.051916921 | NA | 1 |
| 3.244717949 | -0.107952235 | NA | 1 |
| 3.230242066 | 0.031283498 | NA | 1 |
| 3.229523057 | 0.120412464 | NA | 1 |
| 3.235405752 | -0.40725874 | NA | 1 |
| 3.234718071 | -0.005347129 | NA | 1 |
| 3.233581861 | 0.021965323 | NA | 1 |
| 3.238718243 | 0.124737235 | NA | 1 |
| 3.23958563 | 0.104547503 | NA | 1 |
| 3.236418918 | -0.124456565 | NA | 1 |
| 3.237415116 | 0.380431312 | NA | 1 |
| 3.239061239 | 0.489586833 | NA | 1 |
| 3.234718071 | -0.005347129 | NA | 1 |
| 3.242357668 | 0.13353723 | NA | 1 |
| 3.234352886 | -0.104558449 | NA | 1 |
| 3.237280374 | -0.096718262 | NA | 1 |
| 1.824729445 | -0.999425235 | NA | 1 |
| 1.752864305 | -1.251057542 | NA | 1 |
| 1.375358207 | -1.983744466 | NA | 1 |
| 3.236508108 | -0.383148755 | NA | 1 |
| 3.237415116 | 0.380431312 | NA | 1 |
| 3.235881419 | 0.051489578 | NA | 1 |
| 3.239327494 | -0.033150734 | NA | 1 |
| 3.232954816 | -0.245995669 | NA | 1 |
| 3.231834795 | 0.133083632 | NA | 1 |
| 3.232555063 | 0.319590269 | NA | 1 |
| 3.232680695 | -0.000976742 | NA | 1 |
| 1.724049304 | -0.171125448 | NA | 1 |
| 3.234345791 | 0.319717181 | NA | 1 |
| 3.234101691 | -0.070471784 | NA | 1 |
| 3.232136974 | -0.377487992 | NA | 1 |

| | | | |
|---|---|---|---|
| 3.238089196 | 0.233789855 | NA | 1 |
| 3.242174492 | -0.263918753 | NA | 1 |
| 3.239494538 | 0.250536782 | NA | 1 |
| 3.236555794 | -0.111696653 | NA | 1 |
| 3.24091153 | -0.049850967 | NA | 1 |
| 1.866653153 | 0.117428384 | NA | 1 |
| 2.726824834 | -1.01233905 | NA | 1 |
| 3.230189697 | -0.440023193 | NA | 1 |
| 2.664572763 | 1.145323522 | NA | 1 |
| 3.234781058 | -0.048991468 | NA | 1 |
| 3.237722073 | -0.128000081 | NA | 1 |
| 3.238424349 | 0.336216911 | NA | 1 |
| 3.236935128 | 0.336854864 | NA | 1 |
| 3.240913345 | 0.132347664 | NA | 1 |
| 3.23351638 | -0.06063472 | NA | 1 |
| 3.234868317 | -0.395556147 | NA | 1 |
| 3.237400951 | -0.30856655 | NA | 1 |
| 3.239587847 | -0.265192914 | NA | 1 |
| 3.238926814 | -0.165182953 | NA | 1 |
| 0.98478117 | -1.143946101 | NA | 1 |
| 3.240913345 | 0.132347664 | NA | 1 |
| 3.237772862 | 0.652156449 | NA | 1 |
| 3.239468239 | -0.354408975 | NA | 1 |
| 3.239940622 | -0.112923491 | NA | 1 |
| 3.239752581 | 0.260749628 | NA | 1 |
| 3.240396439 | 0.11309605 | NA | 1 |
| 3.237412304 | 0.036009146 | NA | 1 |
| 3.238771723 | 0.431380837 | NA | 1 |
| 3.234815092 | -0.420699726 | NA | 1 |
| 3.236935128 | 0.336854864 | NA | 1 |
| 3.22757191 | -0.290183181 | NA | 1 |
| 3.243613354 | 0.031341468 | NA | 1 |
| 3.227792453 | 0.222335445 | NA | 1 |
| 3.234948178 | 0.308901878 | NA | 1 |
| 2.986686431 | -0.952049704 | NA | 1 |
| 3.235035473 | 0.024806687 | NA | 1 |
| 3.2385235 | 0.020941665 | NA | 1 |
| 2.112463914 | -2.009193868 | NA | 1 |
| 3.237319605 | 0.516529305 | NA | 1 |
| 3.242186492 | 0.145127849 | NA | 1 |
| 3.235502434 | -0.312316133 | NA | 1 |
| 3.238928506 | 0.051972078 | NA | 1 |
| 2.13205743 | 0.174136846 | NA | 1 |
| 3.244605085 | 0.034162999 | NA | 1 |
| 2.160056439 | -0.487272486 | NA | 1 |

| | | | |
| --- | --- | --- | --- |
| 3.234220749 | -0.174582885 | NA | 1 |
| 3.23744472 | -0.265415619 | NA | 1 |
| 3.236953203 | -0.040883253 | NA | 1 |
| 3.22757191 | -0.290183181 | NA | 1 |
| 1.992689127 | 0.365726758 | NA | 1 |
| 3.231862608 | -0.383694241 | NA | 1 |
| 2.841742934 | 0.076907071 | NA | 1 |
| 3.228092899 | -0.426956799 | NA | 1 |
| 3.24087729 | -0.164626158 | NA | 1 |
| 3.23369225 | 0.183098334 | NA | 1 |
| 1.139724329 | -2.266244135 | NA | 1 |
| 3.237545156 | -0.293408947 | NA | 1 |
| 3.235220676 | 0.275164034 | NA | 1 |
| 3.236145447 | -0.309871598 | NA | 1 |
| 3.237722073 | -0.128000081 | NA | 1 |
| 1.640700225 | -0.430476127 | NA | 1 |
| 3.235258461 | -0.040899231 | NA | 1 |
| 3.23586798 | -0.355527253 | NA | 1 |
| 3.23526602 | 0.035316604 | NA | 1 |
| 3.230077186 | 0.084462301 | NA | 1 |
| 3.232608101 | -0.321524759 | NA | 1 |
| 1.548537892 | -2.704866325 | NA | 1 |
| 1.985260976 | -1.079509663 | NA | 1 |
| 3.233349858 | -0.392445189 | NA | 1 |
| 1.99040092 | 0.629950046 | NA | 1 |
| 3.231242446 | 1.050226376 | NA | 1 |
| 3.238006247 | 0.309531011 | NA | 1 |
| 2.630869015 | -0.372714161 | NA | 1 |
| 3.236460122 | 0.44648045 | NA | 1 |
| 3.239826948 | -0.195983293 | NA | 1 |
| 3.24340561 | 0.095748257 | NA | 1 |
| 3.238962405 | -0.181376471 | NA | 1 |
| 2.029196702 | -0.797857795 | NA | 1 |
| 3.244211091 | -0.006332642 | NA | 1 |
| 3.237673799 | 0.093670069 | NA | 1 |
| 1.697983556 | 0.029970391 | NA | 1 |
| 3.240830607 | -0.123672589 | NA | 1 |
| 3.233751833 | 0.053632501 | NA | 1 |
| 3.243028319 | -0.018851272 | NA | 1 |
| 2.86490237 | 0.430769216 | NA | 1 |
| 3.23415626 | -0.168524298 | NA | 1 |
| 3.239558108 | -0.169172816 | NA | 1 |
| 3.22807121 | 0.020586945 | NA | 1 |
| 3.233947054 | -0.455701741 | NA | 1 |
| 3.235205531 | -0.019063401 | NA | 1 |

| | | | |
|---:|---:|:---|---:|
| 0.791647729 | -0.870009412 | NA | 1 |
| 3.237686693 | -0.531862479 | NA | 1 |
| 3.232064394 | 0.223453595 | NA | 1 |
| 3.234767926 | 0.27730539 | NA | 1 |
| 3.237722073 | -0.128000081 | NA | 1 |
| 3.234981781 | -0.079077151 | NA | 1 |
| 2.150442241 | -0.194271884 | NA | 1 |
| 3.244715017 | -0.031034474 | NA | 1 |
| 3.234549436 | 0.126982979 | NA | 1 |
| 3.238634865 | -0.246645509 | NA | 1 |
| 3.236443802 | 0.419637529 | NA | 1 |
| 3.241021151 | -0.118293953 | NA | 1 |
| 3.238013781 | 0.252374748 | NA | 1 |
| 3.234257586 | -0.043203676 | NA | 1 |
| 3.239181087 | -0.042989433 | NA | 1 |
| 3.236641813 | -0.278131896 | NA | 1 |
| 3.231644909 | -0.37780165 | NA | 1 |
| 3.236641813 | -0.278131896 | NA | 1 |
| 3.237314509 | -0.381564635 | NA | 1 |
| 1.646970356 | -1.139021683 | NA | 1 |
| 3.239064492 | 0.091479432 | NA | 1 |
| 3.233106064 | 0.606225847 | NA | 1 |
| 3.23287324 | -0.323248338 | NA | 1 |
| 2.154625468 | -0.015595735 | NA | 1 |
| 3.23267391 | -0.147945667 | NA | 1 |
| 3.2357836 | 0.123225965 | NA | 1 |
| 3.237036674 | 0.066525704 | NA | 1 |
| 3.233638806 | 0.36178711 | NA | 1 |
| 3.237381947 | 0.033489995 | NA | 1 |
| 2.339468268 | -0.383367692 | NA | 1 |
| 3.236687929 | -0.474571338 | NA | 1 |
| 3.238166097 | 0.27092346 | NA | 1 |
| 3.242241885 | 0.079851466 | NA | 1 |
| 3.233525144 | -0.017215318 | NA | 1 |
| 3.237086043 | -0.233643133 | NA | 1 |
| 3.236328194 | -0.080032427 | NA | 1 |
| 3.231202956 | -0.081701551 | NA | 1 |
| 3.232746385 | 0.085823847 | NA | 1 |
| 0.786404671 | 2.400447842 | NA | 1 |
| 3.23289448 | 0.148039698 | NA | 1 |
| 3.237743098 | -0.363492301 | NA | 1 |
| 3.24360082 | 0.001831705 | NA | 1 |
| 3.229046685 | -0.011393587 | NA | 1 |
| 3.231156152 | -0.444946192 | NA | 1 |
| 3.242174992 | -0.118285042 | NA | 1 |

| | | | |
| --- | --- | --- | --- |
| 3.237607499 | -0.105644792 | NA | 1 |
| 3.232665366 | 0.319650861 | NA | 1 |
| 0.935910359 | 1.014092209 | NA | 1 |
| 3.235133841 | -0.354468715 | NA | 1 |
| 2.389640805 | -1.015116725 | NA | 1 |
| 3.240913982 | 0.082805771 | NA | 1 |
| 3.240005129 | 0.248506569 | NA | 1 |
| 3.23420166 | 0.617018662 | NA | 1 |
| 3.238331491 | 0.014687767 | NA | 1 |
| 1.658380752 | 0.436194106 | NA | 1 |
| 3.24039341 | 0.214264306 | NA | 1 |
| 3.236145576 | 0.011139475 | NA | 1 |
| 2.634234099 | -0.929809161 | NA | 1 |
| 3.237872061 | -0.242765809 | NA | 1 |
| 3.23922645 | 0.011787436 | NA | 1 |
| 3.235496305 | -0.006313963 | NA | 1 |
| 2.621314543 | 0.589453467 | NA | 1 |
| 3.226180487 | -0.19818194 | NA | 1 |
| 3.236935128 | 0.336854864 | NA | 1 |
| 3.235464051 | -0.866255668 | NA | 1 |
| 3.231771149 | 0.293375347 | NA | 1 |
| 3.231771149 | 0.293375347 | NA | 1 |
| 0.825658747 | -1.23735382 | NA | 1 |
| 1.914387354 | 0.144777498 | NA | 1 |
| 3.018796481 | 0.051877502 | NA | 1 |
| 3.238471044 | 0.52523549 | NA | 1 |
| 3.242015149 | 0.051758152 | NA | 1 |
| 3.234007926 | -0.106061305 | NA | 1 |
| 3.240965734 | -0.319291376 | NA | 1 |
| 3.23802052 | -0.001344497 | NA | 1 |
| 3.237901063 | 0.073857904 | NA | 1 |
| 1.087380219 | -1.032345979 | NA | 1 |
| 3.235255698 | 0.052028828 | NA | 1 |
| 1.687124692 | -2.242923402 | NA | 1 |
| 3.242912738 | -0.072362519 | NA | 1 |
| 3.235855721 | 0.012401213 | NA | 1 |
| 2.923310568 | -1.152061088 | NA | 1 |
| 3.238270493 | 0.685339364 | NA | 1 |
| 3.237854619 | -0.034184046 | NA | 1 |
| 3.237333824 | 0.07906205 | NA | 1 |
| 3.239353146 | -0.132182527 | NA | 1 |
| 3.237073766 | -0.172408818 | NA | 1 |
| 3.237199776 | 0.349653753 | NA | 1 |
| 2.704928011 | -0.248420227 | NA | 1 |
| 3.242271314 | 0.273689674 | NA | 1 |

| | | | |
|---|---|---|---|
| 3.235730665 | 0.113417726 | NA | 1 |
| 3.23506289 | 0.298550501 | NA | 1 |
| 3.233788046 | 0.483256865 | NA | 1 |
| 3.235049029 | 0.236431643 | NA | 1 |
| 2.151482126 | -0.227655438 | NA | 1 |
| 3.238389753 | -0.293715199 | NA | 1 |
| 1.245249577 | 0.625118458 | NA | 1 |
| 3.240294818 | 0.048990672 | NA | 1 |
| 3.234719745 | -0.218870067 | NA | 1 |
| 3.239860208 | 0.213112234 | NA | 1 |
| 3.242548629 | 0.020132454 | NA | 1 |
| 2.871971096 | 0.049995601 | NA | 1 |
| 3.23927626 | 0.403320974 | NA | 1 |
| 3.240946547 | -0.226134803 | NA | 1 |
| 3.240524156 | 0.083263658 | NA | 1 |
| 3.226496593 | -0.762109359 | NA | 1 |
| 3.236555794 | -0.111696653 | NA | 1 |
| 2.67456997 | -0.28645071 | NA | 1 |
| 3.235974755 | 0.501930757 | NA | 1 |
| 3.236094686 | 0.083820146 | NA | 1 |
| 3.234515269 | -0.02181797 | NA | 1 |
| 3.243642443 | -0.084862245 | NA | 1 |
| 3.233349858 | -0.392445189 | NA | 1 |
| 1.074952755 | 1.277189963 | NA | 1 |
| 3.237809423 | -0.287395528 | NA | 1 |
| 3.236186596 | -0.550345571 | NA | 1 |
| 3.24130268 | 0.123407214 | NA | 1 |
| 3.232643134 | -0.732142159 | NA | 1 |
| 3.239666716 | 0.13504157 | NA | 1 |
| 3.242736455 | 0.078869447 | NA | 1 |
| 3.230371959 | 0.109747078 | NA | 1 |
| 0.719808474 | 0.353379762 | NA | 1 |
| 3.237548753 | -0.198258895 | NA | 1 |
| 3.228033523 | -0.385036522 | NA | 1 |
| 3.242582949 | -0.042275689 | NA | 1 |
| 3.232645951 | -0.183855072 | NA | 1 |
| 3.235389932 | -0.091874474 | NA | 1 |
| 3.229769066 | -0.255237561 | NA | 1 |
| 3.235307885 | 0.001941706 | NA | 1 |
| 3.230454694 | -0.251906789 | NA | 1 |
| 2.7422643 | -0.186522669 | NA | 1 |
| 3.235361726 | -0.530904633 | NA | 1 |
| 3.235274487 | -0.434321146 | NA | 1 |
| 3.234274552 | -0.241483802 | NA | 1 |
| 3.239571677 | 0.042933562 | NA | 1 |

| | | | |
|---|---|---|---|
| 3.240949996 | 0.203480945 | NA | 1 |
| 3.236484333 | 0.033569244 | NA | 1 |
| 3.231115018 | -0.299200546 | NA | 1 |
| 3.237509526 | 0.158234337 | NA | 1 |
| 3.23849295 | -0.186286761 | NA | 1 |
| 3.229836405 | -0.039578886 | NA | 1 |
| 1.951532203 | -1.02350479 | NA | 1 |
| 3.237209771 | 0.459064903 | NA | 1 |
| 0.76762356 | -0.656817373 | NA | 1 |
| 3.241451286 | 0.02231505 | NA | 1 |
| 3.238675999 | 0.134068061 | NA | 1 |
| 3.235565815 | 0.018105105 | NA | 1 |
| 3.235966162 | 0.307844646 | NA | 1 |
| 2.177305454 | -0.204381275 | NA | 1 |
| 3.232699604 | -0.356979082 | NA | 1 |
| 3.246115012 | 0.064736585 | NA | 1 |
| 3.24148667 | -0.106115324 | NA | 1 |
| 3.24324223 | -0.040780876 | NA | 1 |
| 3.235219083 | 0.66008302 | NA | 1 |
| 3.238619479 | 0.224064186 | NA | 1 |
| 3.236597058 | 0.664584454 | NA | 1 |
| 3.235767875 | 0.06405119 | NA | 1 |
| 3.232093165 | 0.339138301 | NA | 1 |
| 3.238829101 | 0.040860557 | NA | 1 |
| 3.234978018 | -0.055799384 | NA | 1 |
| 3.238768937 | 0.734227505 | NA | 1 |
| 3.236237364 | 0.271309722 | NA | 1 |
| 3.232430489 | -0.584583361 | NA | 1 |
| 3.237231222 | -0.392064042 | NA | 1 |
| 3.239192374 | -0.565306337 | NA | 1 |
| 3.23635894 | -0.162969052 | NA | 1 |
| 1.747291686 | -0.394078787 | NA | 1 |
| 3.234869613 | -0.276326184 | NA | 1 |
| 1.694788375 | 0.310929855 | NA | 1 |
| 3.229664524 | -0.014092107 | NA | 1 |
| 3.236516675 | 0.02037466 | NA | 1 |
| 3.235948113 | -0.230023153 | NA | 1 |
| 3.237388977 | 0.052078909 | NA | 1 |
| 3.237475236 | -0.536915972 | NA | 1 |
| 2.168093849 | -0.099578076 | NA | 1 |
| 3.233754076 | -0.223034125 | NA | 1 |
| 3.240361057 | -0.04082747 | NA | 1 |
| 3.234016186 | -0.155097484 | NA | 1 |
| 3.237262324 | -0.032544444 | NA | 1 |
| 3.231626036 | -0.085027642 | NA | 1 |

| | | | |
|---|---|---|---|
| 3.236840748 | 0.509799917 | NA | 1 |
| 3.23648936 | 0.051702262 | NA | 1 |
| 3.235654533 | 0.231725154 | NA | 1 |
| 3.238128227 | -0.474483716 | NA | 1 |
| 3.233067775 | 0.379528594 | NA | 1 |
| 0.709127421 | -1.554113052 | NA | 1 |
| 3.230081669 | -0.121774311 | NA | 1 |
| 3.230191533 | 0.020610116 | NA | 1 |
| 3.236762353 | -0.173523704 | NA | 1 |
| 3.242163346 | 0.020148176 | NA | 1 |
| 3.241433307 | 0.075169049 | NA | 1 |
| 3.237120179 | -0.442924382 | NA | 1 |
| 3.236745459 | -0.040960076 | NA | 1 |
| 3.234614133 | -0.57427895 | NA | 1 |
| 3.235622085 | -0.030098252 | NA | 1 |
| 3.238810823 | -0.37067318 | NA | 1 |
| 3.238410976 | 0.032645387 | NA | 1 |
| 3.236165753 | -0.433929471 | NA | 1 |
| 3.236089825 | 0.07586705 | NA | 1 |
| 3.235231065 | 0.121247413 | NA | 1 |
| 3.232982839 | -0.358162924 | NA | 1 |
| 3.244021629 | -0.054053323 | NA | 1 |
| 3.244429652 | -0.044730431 | NA | 1 |
| 3.235910446 | 0.001142275 | NA | 1 |
| 3.231662145 | -0.238773427 | NA | 1 |
| 3.234732571 | 0.695557791 | NA | 1 |
| 3.234889863 | -0.154437855 | NA | 1 |
| 3.23551555 | -0.639267177 | NA | 1 |
| 2.056285479 | -0.657930945 | NA | 1 |
| 3.240108062 | 0.038264074 | NA | 1 |
| 3.230717995 | 0.326824614 | NA | 1 |
| 3.238359185 | -0.328273907 | NA | 1 |
| 2.581989946 | 0.702271855 | NA | 1 |
| 3.238919052 | -0.373881989 | NA | 1 |
| 3.238262155 | 0.355773174 | NA | 1 |
| 3.24287616 | -0.010693309 | NA | 1 |
| 1.601738565 | -0.237328718 | NA | 1 |
| 3.243084207 | 0.193786831 | NA | 1 |
| 3.239898823 | -0.072499509 | NA | 1 |
| 1.522300245 | -0.986803608 | NA | 1 |
| 3.238856435 | 0.042599445 | NA | 1 |
| 3.23577221 | 0.020405167 | NA | 1 |
| 3.229426361 | 0.360194387 | NA | 1 |
| 3.241092431 | -0.060320328 | NA | 1 |
| 3.24340923 | 0.134887055 | NA | 1 |

| | | | |
|---|---|---|---|
| 3.23238994 | 0.528623308 | NA | 1 |
| 3.244155816 | 0.141069945 | NA | 1 |
| 3.235368629 | 0.171322703 | NA | 1 |
| 3.240250554 | -0.281966752 | NA | 1 |
| 3.236969467 | 0.381519114 | NA | 1 |
| 3.235751896 | -0.058753063 | NA | 1 |
| 2.021024747 | -0.716429301 | NA | 1 |
| 3.240302953 | -0.249211939 | NA | 1 |
| 1.644544292 | -3.449563246 | NA | 1 |
| 1.980786488 | -1.59528748 | NA | 1 |
| 3.237461389 | 0.309693156 | NA | 1 |
| 3.232405869 | -0.477860125 | NA | 1 |
| 2.604888226 | 0.460665266 | NA | 1 |
| 3.235650205 | -0.266123694 | NA | 1 |
| 3.235753432 | -0.727860322 | NA | 1 |
| 3.243104639 | -0.022887766 | NA | 1 |
| 3.239898823 | -0.072499509 | NA | 1 |
| 3.237147812 | 0.450311253 | NA | 1 |
| 3.242308035 | -0.040795954 | NA | 1 |
| 3.234216689 | -0.351599658 | NA | 1 |
| 3.230997762 | -0.002332233 | NA | 1 |
| 3.240745487 | 0.052977895 | NA | 1 |
| 3.233858549 | -0.344387155 | NA | 1 |
| 3.239290073 | 0.008307476 | NA | 1 |
| 3.231371115 | -0.220507387 | NA | 1 |
| 3.241132146 | 0.061818695 | NA | 1 |
| 3.231393042 | 0.012556804 | NA | 1 |
| 3.234475772 | -0.315965702 | NA | 1 |
| 3.240683916 | 0.142143531 | NA | 1 |
| 3.231114093 | 0.250234862 | NA | 1 |
| 3.238657705 | 0.328883202 | NA | 1 |
| 3.233114258 | -0.252962061 | NA | 1 |
| 3.23549759 | -0.01843606 | NA | 1 |
| 3.241652122 | 0.099439898 | NA | 1 |
| 3.236373079 | 0.210591255 | NA | 1 |
| 3.237560694 | -0.261990758 | NA | 1 |
| 3.236046448 | -0.657629048 | NA | 1 |
| 2.01355677 | 0.954471281 | NA | 1 |
| 3.232863037 | -0.452013637 | NA | 1 |
| 3.234063965 | 0.421902719 | NA | 1 |
| 2.060549422 | 0.585809673 | NA | 1 |
| 3.23153643 | 0.14007902 | NA | 1 |
| 3.237444566 | 0.380681831 | NA | 1 |
| 0.746229815 | -0.109566215 | NA | 1 |
| 3.234534012 | -0.541180332 | NA | 1 |

| | | | |
|---:|---:|---|---:|
| 3.241220284 | -0.205960802 | NA | 1 |
| 3.243426232 | 0.187844027 | NA | 1 |
| 3.231738633 | 0.056283628 | NA | 1 |
| 3.234630155 | -0.477763009 | NA | 1 |
| 3.24177249 | -0.042289927 | NA | 1 |
| 3.23473237 | 0.033873437 | NA | 1 |
| 3.230414009 | -0.012629091 | NA | 1 |
| 0.951356346 | 0.165048716 | NA | 1 |
| 3.235405398 | -0.58559652 | NA | 1 |
| 3.239140407 | 0.546530511 | NA | 1 |
| 3.238845787 | -0.345168143 | NA | 1 |
| 3.234324077 | -0.718792084 | NA | 1 |
| 3.232336275 | -0.184671205 | NA | 1 |
| 3.235177901 | -0.182450229 | NA | 1 |
| 3.238104801 | 0.011821953 | NA | 1 |
| 3.23427126 | 0.230974584 | NA | 1 |
| 3.23452955 | -0.061830944 | NA | 1 |
| 2.114195292 | 0.20456549 | NA | 1 |
| 3.237756617 | -0.085858764 | NA | 1 |
| 3.241581396 | -0.047147529 | NA | 1 |
| 2.674400022 | -0.107714646 | NA | 1 |
| 1.06840121 | 0.166432102 | NA | 1 |
| 2.103748236 | -0.963975026 | NA | 1 |
| 3.241813728 | 0.000589006 | NA | 1 |
| 3.242110851 | 0.151406228 | NA | 1 |
| 2.075976451 | -0.648492137 | NA | 1 |
| 3.232986546 | -0.274337806 | NA | 1 |
| 3.235045302 | -0.843390079 | NA | 1 |
| 3.232582511 | -0.342624109 | NA | 1 |
| 2.045330274 | -0.64282526 | NA | 1 |
| 3.23549852 | 0.138947232 | NA | 1 |
| 3.234504356 | 0.582937398 | NA | 1 |
| 3.235235776 | -0.202829785 | NA | 1 |
| 3.232445129 | 0.002210518 | NA | 1 |
| 3.236122057 | 0.03457758 | NA | 1 |
| 3.24324415 | 0.200326648 | NA | 1 |
| 3.236936382 | -0.557258308 | NA | 1 |
| 3.231328354 | -0.362461978 | NA | 1 |
| 0.815760594 | 1.042290184 | NA | 1 |
| 3.231319678 | -0.131234771 | NA | 1 |
| 3.230107379 | -0.388527443 | NA | 1 |
| 3.230228981 | -0.228430973 | NA | 1 |
| 3.238647603 | 0.436497065 | NA | 1 |
| 3.241432086 | -0.165738865 | NA | 1 |
| 2.012392853 | 0.719420067 | NA | 1 |

| | | | |
|---|---|---|---|
| 3.238577269 | 0.060320632 | NA | 1 |
| 3.233349858 | -0.392445189 | NA | 1 |
| 3.231826081 | 0.156027401 | NA | 1 |
| 3.234447345 | 0.646930403 | NA | 1 |
| 3.235095163 | -0.133463621 | NA | 1 |
| 3.236249454 | 0.125987074 | NA | 1 |
| 3.235464923 | -0.373202572 | NA | 1 |
| 3.244523851 | 0.008205525 | NA | 1 |
| 3.230547952 | 0.426009965 | NA | 1 |
| 3.238658454 | -0.099567076 | NA | 1 |
| 3.242432897 | 0.100842455 | NA | 1 |
| 3.233259557 | -0.168709155 | NA | 1 |
| 3.238306384 | -0.185526249 | NA | 1 |
| 3.235431439 | 0.357094684 | NA | 1 |
| 3.235462017 | -0.228474182 | NA | 1 |
| 3.238621882 | 0.434599142 | NA | 1 |
| 3.236489042 | 0.063429478 | NA | 1 |
| 3.240634981 | -0.077307926 | NA | 1 |
| 3.23308681 | -0.471909876 | NA | 1 |
| 2.071965037 | -0.869614524 | NA | 1 |
| 1.920727878 | -1.078727362 | NA | 1 |
| 3.24016655 | -0.349613677 | NA | 1 |
| 3.233502695 | -0.550458716 | NA | 1 |
| 3.239360634 | 0.020260295 | NA | 1 |
| 3.2385235 | 0.020941665 | NA | 1 |
| 3.22922077 | -0.32678256 | NA | 1 |
| 3.23511557 | -0.242711865 | NA | 1 |
| 3.243243845 | 0.076995472 | NA | 1 |
| 2.707513792 | -0.009132825 | NA | 1 |
| 3.241948279 | 0.280728241 | NA | 1 |
| 3.232774296 | 0.135999243 | NA | 1 |
| 1.818999281 | 1.424601132 | NA | 1 |
| 3.232964742 | 0.294023856 | NA | 1 |
| 3.233221167 | 0.732629533 | NA | 1 |
| 3.232530832 | -0.515350005 | NA | 1 |
| 3.236972961 | -0.088275857 | NA | 1 |
| 3.233246571 | -0.180211055 | NA | 1 |
| 3.241132146 | 0.061818695 | NA | 1 |
| 3.2367774 | 0.126607945 | NA | 1 |
| 3.236414443 | 0.250663562 | NA | 1 |
| 3.233793504 | 0.289460631 | NA | 1 |
| 3.234066986 | -0.648100668 | NA | 1 |
| 0.665789013 | 1.33020063 | NA | 1 |
| 3.235999236 | -0.237477326 | NA | 1 |
| 3.237648304 | 0.035084148 | NA | 1 |

| | | | |
|---|---|---|---|
| 3.238061503 | 0.413805014 | NA | 1 |
| 1.319551805 | -0.654894417 | NA | 1 |
| 3.231341033 | 0.090197393 | NA | 1 |
| 1.322456527 | -0.547188866 | NA | 1 |
| 3.230809798 | -0.401110354 | NA | 1 |
| 3.237885304 | 0.342082776 | NA | 1 |
| 3.231799265 | -0.089682074 | NA | 1 |
| 3.238511042 | 0.351151384 | NA | 1 |
| 3.240465972 | -0.194308635 | NA | 1 |
| 3.236798217 | -0.221232799 | NA | 1 |
| 3.238349965 | 0.255386225 | NA | 1 |
| 3.234837799 | -0.354502196 | NA | 1 |
| 2.555007661 | -0.706893105 | NA | 1 |
| 3.236358259 | -0.397637653 | NA | 1 |
| 3.234483389 | 0.515575468 | NA | 1 |
| 3.234979748 | 0.640677717 | NA | 1 |
| 3.234428534 | -0.577559654 | NA | 1 |
| 3.244786195 | 0.020042972 | NA | 1 |
| 2.602980794 | 0.625037187 | NA | 1 |
| 3.237935815 | -0.274463963 | NA | 1 |
| 3.230004186 | 0.226841096 | NA | 1 |
| 3.238403369 | 0.020298706 | NA | 1 |
| 3.236246416 | 0.045353895 | NA | 1 |
| 3.230173853 | 0.017523226 | NA | 1 |
| 2.688882373 | 0.211627263 | NA | 1 |
| 3.239274358 | -0.270799476 | NA | 1 |
| 3.232462715 | 0.076614793 | NA | 1 |
| 2.644907825 | -0.636947398 | NA | 1 |
| 3.233116207 | -0.003954201 | NA | 1 |
| 3.238198385 | -0.345538236 | NA | 1 |
| 3.244332171 | -0.01239454 | NA | 1 |
| 3.235372892 | 0.007842988 | NA | 1 |
| 3.239760228 | -0.272445009 | NA | 1 |
| 1.608203014 | -0.530902309 | NA | 1 |
| 3.23465387 | -0.5281015 | NA | 1 |
| 3.237427835 | 0.053689444 | NA | 1 |
| 3.229692658 | -0.351450477 | NA | 1 |
| 1.952309073 | 0.919761966 | NA | 1 |
| 3.232263542 | 0.143727992 | NA | 1 |
| 3.240893819 | 0.101535271 | NA | 1 |
| 3.236524004 | 0.26298369 | NA | 1 |
| 3.234475431 | -0.505353483 | NA | 1 |
| 3.238325571 | -0.275935018 | NA | 1 |
| 3.232474079 | 0.189805221 | NA | 1 |
| 2.133585211 | 0.569282659 | NA | 1 |

| | | | |
| --- | --- | --- | --- |
| 2.68370217 | -0.264056961 | NA | 1 |
| 3.233550103 | -0.355148451 | NA | 1 |
| 3.235433106 | -0.560464313 | NA | 1 |
| 3.23851778 | -0.053338542 | NA | 1 |
| 3.231884322 | 0.05895642 | NA | 1 |
| 3.232006473 | 0.197512731 | NA | 1 |
| 3.235352012 | 0.377164917 | NA | 1 |
| 3.236974602 | -0.550754045 | NA | 1 |
| 3.234451883 | 0.014072415 | NA | 1 |
| 3.239160409 | -0.06315424 | NA | 1 |
| 3.232611449 | 0.2867024 | NA | 1 |
| 3.241509897 | -0.141117084 | NA | 1 |
| 3.235222666 | 0.193288357 | NA | 1 |
| 3.24550608 | 0.050989241 | NA | 1 |
| 2.633364935 | 0.55972585 | NA | 1 |
| 3.234076769 | 0.015218518 | NA | 1 |
| 3.241561244 | 0.057949934 | NA | 1 |
| 3.233450252 | 0.259894412 | NA | 1 |
| 3.239401117 | 0.255446263 | NA | 1 |
| 3.236039443 | 0.065478405 | NA | 1 |
| 3.233456668 | 0.037848467 | NA | 1 |
| 3.24019241 | -0.030347701 | NA | 1 |
| 3.236757952 | 0.013457856 | NA | 1 |
| 3.231560586 | 0.351249718 | NA | 1 |
| 3.236020996 | 0.329276151 | NA | 1 |
| 3.233329511 | -0.22994786 | NA | 1 |
| 0.729873861 | 0.074649399 | NA | 1 |
| 3.241734476 | -0.098215053 | NA | 1 |
| 3.239609069 | -0.03295314 | NA | 1 |
| 3.240133303 | 0.095883352 | NA | 1 |
| 3.237974121 | 0.020315959 | NA | 1 |
| 3.232888075 | 0.144827536 | NA | 1 |
| 1.565218298 | 0.802948776 | NA | 1 |
| 3.234915358 | 0.31815411 | NA | 1 |
| 3.234170581 | 0.007391391 | NA | 1 |
| 3.231645777 | 0.045309186 | NA | 1 |
| 3.240369439 | -0.123362451 | NA | 1 |
| 3.238449783 | -0.26236267 | NA | 1 |
| 2.165569634 | -0.491096611 | NA | 1 |
| 3.232497975 | -0.581728808 | NA | 1 |
| 3.235675586 | -0.051947971 | NA | 1 |
| 3.239146506 | 0.477440684 | NA | 1 |
| 2.652865797 | -0.309924046 | NA | 1 |
| 3.23392705 | 0.77155937 | NA | 1 |
| 3.241225999 | -0.010674088 | NA | 1 |

| | | | |
|---:|---:|---|---:|
| 3.231480927 | -0.163106409 | NA | 1 |
| 3.233061037 | 0.244824922 | NA | 1 |
| 3.231435504 | 0.164066149 | NA | 1 |
| 3.234257732 | 0.398895706 | NA | 1 |
| 3.231795718 | 0.220339121 | NA | 1 |
| 1.549826083 | -0.562009647 | NA | 1 |
| 2.137950674 | 0.125499131 | NA | 1 |
| 3.2371985 | 0.020347146 | NA | 1 |
| 3.230409407 | -0.224798755 | NA | 1 |
| 2.037290543 | -0.664247049 | NA | 1 |
| 3.236482759 | 0.015835455 | NA | 1 |
| 3.233614077 | 0.342943525 | NA | 1 |
| 3.235302992 | -0.272111186 | NA | 1 |
| 3.242751417 | 0.040446013 | NA | 1 |
| 3.239597253 | 0.028852389 | NA | 1 |
| 3.234319258 | 0.424985869 | NA | 1 |
| 3.240563681 | -0.050357589 | NA | 1 |
| 3.235420017 | -0.035882614 | NA | 1 |
| 3.232000133 | -0.254811677 | NA | 1 |
| 3.235830588 | -0.0656633 | NA | 1 |
| 3.239898823 | -0.072499509 | NA | 1 |
| 3.234570139 | -0.349825989 | NA | 1 |
| 3.236786612 | -0.418458138 | NA | 1 |
| 3.23976193 | -0.061318698 | NA | 1 |
| 3.233001495 | -0.06184855 | NA | 1 |
| 3.229003624 | 0.069018903 | NA | 1 |
| 3.238730562 | -0.028832869 | NA | 1 |
| 3.230633244 | -0.441321724 | NA | 1 |
| 3.235402416 | 0.193557757 | NA | 1 |
| 3.233250416 | 0.189843296 | NA | 1 |
| 3.242015149 | 0.051758152 | NA | 1 |
| 3.23526602 | 0.035316604 | NA | 1 |
| 2.036991843 | -0.690812921 | NA | 1 |
| 3.235284408 | -0.048814778 | NA | 1 |
| 3.234234457 | -0.284994223 | NA | 1 |
| 3.230597164 | 0.476670189 | NA | 1 |
| 3.24023314 | 0.064636915 | NA | 1 |
| 3.236564567 | 0.111499879 | NA | 1 |
| 3.239360634 | 0.020260295 | NA | 1 |
| 3.235075041 | -0.738612157 | NA | 1 |
| 3.229110161 | -0.117023423 | NA | 1 |
| 3.239890736 | 0.103844916 | NA | 1 |
| 2.762639239 | 0.007929963 | NA | 1 |
| 3.239360634 | 0.020260295 | NA | 1 |
| 3.237751529 | 0.318565114 | NA | 1 |

| | | | |
|---|---|---|---|
| 3.236571876 | -0.237623943 | NA | 1 |
| 3.232380606 | 0.207444299 | NA | 1 |
| 2.072432899 | 0.422205878 | NA | 1 |
| 3.241304195 | -0.083431361 | NA | 1 |
| 3.238713781 | 0.322511267 | NA | 1 |
| 3.238178932 | -0.049868064 | NA | 1 |
| 3.236557537 | -0.492725158 | NA | 1 |
| 3.231821903 | 0.013108628 | NA | 1 |
| 3.235621389 | -0.87244364 | NA | 1 |
| 3.240890502 | 0.245515031 | NA | 1 |
| 2.65419865 | -0.587158461 | NA | 1 |
| 3.237233242 | -0.03462014 | NA | 1 |
| 1.993851751 | -0.712712111 | NA | 1 |
| 0.952831021 | 0.011152531 | NA | 1 |
| 3.229342848 | 0.229112522 | NA | 1 |
| 2.087006159 | -0.770035321 | NA | 1 |
| 3.237938975 | -0.313779535 | NA | 1 |
| 3.233044269 | -0.59990678 | NA | 1 |
| 3.240779978 | -0.233771027 | NA | 1 |
| 3.233614294 | 0.412622478 | NA | 1 |
| 3.241853941 | 0.309291149 | NA | 1 |
| 3.238042756 | -0.329796272 | NA | 1 |
| 3.239200193 | -0.46875292 | NA | 1 |
| 3.234203022 | 0.245398657 | NA | 1 |
| 3.238963451 | 0.009697727 | NA | 1 |
| 3.240868278 | 0.059655702 | NA | 1 |
| 3.22914398 | 0.084106922 | NA | 1 |
| 3.242799783 | -0.030716793 | NA | 1 |
| 3.24003101 | -0.00065145 | NA | 1 |
| 3.234277711 | -0.364918219 | NA | 1 |
| 3.239752911 | 0.001091527 | NA | 1 |
| 3.230645126 | 0.030465926 | NA | 1 |
| 0.890810051 | 1.022646075 | NA | 1 |
| 3.232279626 | 0.199863568 | NA | 1 |
| 3.239062654 | -0.173247811 | NA | 1 |
| 3.240147439 | -0.245303577 | NA | 1 |
| 3.238908071 | -0.043579959 | NA | 1 |
| 1.521414509 | -1.10935915 | NA | 1 |
| 3.239558108 | -0.169172816 | NA | 1 |
| 3.237839015 | -0.021985224 | NA | 1 |
| 3.241117255 | -0.104642846 | NA | 1 |
| 2.01208355 | 0.667018932 | NA | 1 |
| 3.238943331 | -0.313219662 | NA | 1 |
| 3.234034493 | -0.405320672 | NA | 1 |
| 3.241954621 | 0.098255684 | NA | 1 |

| | | | |
|---:|---:|:---|---:|
| 3.237382892 | 0.020339732 | NA | 1 |
| 3.237467294 | -0.305682346 | NA | 1 |
| 1.904171215 | -1.220297341 | NA | 1 |
| 3.232836681 | -0.605114405 | NA | 1 |
| 3.238323099 | -0.21653987 | NA | 1 |
| 3.237091786 | 0.289913583 | NA | 1 |
| 1.804380666 | 0.578397268 | NA | 1 |
| 3.236557475 | 0.262955797 | NA | 1 |
| 3.232450118 | -0.031323365 | NA | 1 |
| 0.736764102 | -0.053633817 | NA | 1 |
| 3.235262164 | -0.647706299 | NA | 1 |
| 3.23758567 | 0.003803967 | NA | 1 |
| 3.23400598 | -0.036886586 | NA | 1 |
| 3.240023916 | 0.246787878 | NA | 1 |
| 3.230641716 | 0.049436845 | NA | 1 |
| 3.23327348 | 0.251427666 | NA | 1 |
| 3.235613397 | -0.086418096 | NA | 1 |
| 3.231316577 | -0.442781564 | NA | 1 |
| 3.244451654 | 0.042179895 | NA | 1 |
| 3.243425927 | 0.038787768 | NA | 1 |
| 3.229193616 | -0.362151786 | NA | 1 |
| 3.243092153 | 0.057740529 | NA | 1 |
| 2.129752356 | 0.199715581 | NA | 1 |
| 3.239625818 | -0.070460514 | NA | 1 |
| 3.24228902 | 0.110107296 | NA | 1 |
| 3.235632307 | -0.048041743 | NA | 1 |
| 3.237132907 | 0.144464923 | NA | 1 |
| 0.863908299 | 1.105174482 | NA | 1 |
| 3.242595952 | 0.058167795 | NA | 1 |
| 3.229114745 | -0.025644653 | NA | 1 |
| 3.240945553 | 0.051832419 | NA | 1 |
| 3.236036073 | 0.071671482 | NA | 1 |
| 3.238760175 | -0.072551482 | NA | 1 |
| 3.240815564 | -0.055701481 | NA | 1 |
| 3.238817578 | 0.310948655 | NA | 1 |
| 3.236804477 | -0.057548522 | NA | 1 |
| 3.242015149 | 0.051758152 | NA | 1 |
| 3.233031995 | -0.094484981 | NA | 1 |
| 3.235055103 | -0.045453993 | NA | 1 |
| 3.230504023 | 0.271522701 | NA | 1 |
| 2.143768778 | -0.254681222 | NA | 1 |
| 3.243796115 | 0.012150211 | NA | 1 |
| 3.234254694 | 0.190572932 | NA | 1 |
| 3.238759056 | 0.380470423 | NA | 1 |
| 3.236644088 | 0.103596112 | NA | 1 |

| | | | |
|---|---|---|---|
| 3.242015149 | 0.051758152 | NA | 1 |
| 2.601383929 | 0.319360415 | NA | 1 |
| 3.237603492 | 0.341521812 | NA | 1 |
| 3.243566222 | 0.09150427 | NA | 1 |
| 3.236893036 | -0.471488276 | NA | 1 |
| 3.22967871 | -0.094441804 | NA | 1 |
| 3.231241223 | 0.076194404 | NA | 1 |
| 3.232392773 | -0.02055173 | NA | 1 |
| 3.23268858 | 0.53479111 | NA | 1 |
| 3.229070835 | -0.05953902 | NA | 1 |
| 3.234188559 | -0.307928644 | NA | 1 |
| 3.23068555 | -0.405207873 | NA | 1 |
| 3.236223178 | -0.504143346 | NA | 1 |
| 3.237535771 | 0.044483573 | NA | 1 |
| 2.141886518 | -0.408285581 | NA | 1 |
| 3.232609748 | -0.010104524 | NA | 1 |
| 3.235430185 | -0.943227096 | NA | 1 |
| 1.669203825 | -0.059240494 | NA | 1 |
| 2.65284451 | -0.371445068 | NA | 1 |
| 2.156156093 | -0.237263478 | NA | 1 |
| 3.241628091 | 0.01158401 | NA | 1 |
| 3.232544928 | 0.657045509 | NA | 1 |
| 3.239276327 | -0.010651416 | NA | 1 |
| 3.242182171 | 0.020049999 | NA | 1 |
| 3.232988265 | -0.485476471 | NA | 1 |
| 3.23071751 | -0.27402816 | NA | 1 |
| 2.672280412 | -0.227840075 | NA | 1 |
| 2.033446421 | -0.655400677 | NA | 1 |
| 3.238154566 | -0.252933003 | NA | 1 |
| 3.243762304 | -0.014570992 | NA | 1 |
| 3.235389158 | 0.02294142 | NA | 1 |
| 0.963040328 | 0.166126305 | NA | 1 |
| 2.704441908 | 0.039288803 | NA | 1 |
| 3.232448677 | -0.077474609 | NA | 1 |
| 3.235011676 | -0.351539259 | NA | 1 |
| 3.238627089 | -0.368498215 | NA | 1 |
| 3.230039153 | -0.693234635 | NA | 1 |
| 3.235048672 | 0.043396922 | NA | 1 |
| 3.240114934 | -0.163161621 | NA | 1 |
| 3.234306922 | 0.39998825 | NA | 1 |
| 3.23726244 | 0.346022192 | NA | 1 |
| 3.239200193 | -0.46875292 | NA | 1 |
| 3.232848854 | 0.377404772 | NA | 1 |
| 2.670400057 | -0.630929824 | NA | 1 |
| 3.23604529 | 0.44716451 | NA | 1 |

| | | | |
|---|---|---|---|
| 3.241968484 | -0.031299236 | NA | 1 |
| 3.235182988 | -0.347261826 | NA | 1 |
| 3.237648849 | 0.394002419 | NA | 1 |
| 3.238887315 | -0.356063076 | NA | 1 |
| 3.243248597 | -0.030402397 | NA | 1 |
| 3.238988397 | 0.262404712 | NA | 1 |
| 3.240308122 | 0.051876412 | NA | 1 |
| 3.238147661 | 0.452986585 | NA | 1 |
| 3.232341355 | 0.394609108 | NA | 1 |
| 3.231133139 | -0.366130971 | NA | 1 |
| 3.237929546 | 0.071446761 | NA | 1 |
| 3.238271258 | -0.259743114 | NA | 1 |
| 3.231013827 | 0.20159774 | NA | 1 |
| 0.845934712 | -0.628008586 | NA | 1 |
| 3.233865251 | -0.597770311 | NA | 1 |
| 3.23159426 | -0.067260539 | NA | 1 |
| 3.239127308 | -0.168083006 | NA | 1 |
| 3.233970662 | -0.085631973 | NA | 1 |
| 3.235886818 | 0.113058871 | NA | 1 |
| 2.663513869 | -0.485589586 | NA | 1 |
| 3.237817224 | -0.485970614 | NA | 1 |
| 3.234376374 | 0.215415433 | NA | 1 |
| 3.244913162 | -0.097969377 | NA | 1 |
| 3.235347087 | 0.042442741 | NA | 1 |
| 3.243955713 | 0.069129895 | NA | 1 |
| 3.234936915 | -0.118636328 | NA | 1 |
| 3.239400176 | -0.04084318 | NA | 1 |
| 3.232220234 | -0.13245377 | NA | 1 |
| 3.242221886 | 0.014773738 | NA | 1 |
| 3.234427551 | -0.15615462 | NA | 1 |
| 3.245056491 | 0.074259581 | NA | 1 |
| 3.238624617 | 0.016324694 | NA | 1 |
| 3.235793142 | -0.019140902 | NA | 1 |
| 3.238415621 | 0.532310206 | NA | 1 |
| 3.241276747 | -0.05208797 | NA | 1 |
| 3.230774799 | -0.014001703 | NA | 1 |
| 3.23020231 | 0.640696272 | NA | 1 |
| 3.232815849 | -0.391778867 | NA | 1 |
| 3.241073882 | 0.006271912 | NA | 1 |
| 2.632251898 | 0.589386075 | NA | 1 |
| 3.237569865 | -0.273081216 | NA | 1 |
| 3.234971026 | -0.457668256 | NA | 1 |
| 3.245600598 | 0.032521266 | NA | 1 |
| 3.235303156 | -0.531115564 | NA | 1 |
| 3.243842301 | -0.010704488 | NA | 1 |

| | | | |
|---|---|---|---|
| 3.238462175 | -0.044839263 | NA | 1 |
| 3.232749289 | 0.739982674 | NA | 1 |
| 3.240173114 | 0.061256771 | NA | 1 |
| 3.227256495 | 0.58976145 | NA | 1 |
| 1.952462855 | -0.892851504 | NA | 1 |
| 3.238925954 | -0.042340198 | NA | 1 |
| 3.242590483 | -0.019456521 | NA | 1 |
| 3.238487895 | 0.107074416 | NA | 1 |
| 3.236246416 | 0.045353895 | NA | 1 |
| 3.236977699 | -0.255357728 | NA | 1 |
| 3.235347087 | 0.042442741 | NA | 1 |
| 3.239523046 | 0.036905952 | NA | 1 |
| 3.239309665 | 0.259878977 | NA | 1 |
| 3.231994688 | -0.031853203 | NA | 1 |
| 3.239252429 | -0.39967768 | NA | 1 |
| 3.240380342 | -0.290635655 | NA | 1 |
| 2.677288429 | 0.588783326 | NA | 1 |
| 3.244178789 | 0.056804995 | NA | 1 |
| 3.239759707 | 0.072431192 | NA | 1 |
| 3.236246501 | 0.005898172 | NA | 1 |
| 3.24126102 | 0.100689196 | NA | 1 |
| 1.916931068 | 1.016268931 | NA | 1 |
| 3.229924881 | -0.127991961 | NA | 1 |
| 3.234283602 | 0.036165433 | NA | 1 |
| 3.235490982 | -0.19906906 | NA | 1 |
| 3.235154003 | 0.163597337 | NA | 1 |
| 1.451473708 | 0.050400597 | NA | 1 |
| 3.241576603 | 0.093839803 | NA | 1 |
| 3.233413336 | -0.326649768 | NA | 1 |
| 1.631364489 | 0.226484655 | NA | 1 |
| 3.233366089 | -0.690639874 | NA | 1 |
| 3.232219291 | -0.072856664 | NA | 1 |
| 3.232530832 | -0.515350005 | NA | 1 |
| 3.234367304 | 0.445782961 | NA | 1 |
| 3.237446112 | 0.217261347 | NA | 1 |
| 3.235623616 | -0.289224646 | NA | 1 |
| 2.05950267 | -0.630785617 | NA | 1 |
| 3.231910305 | 0.670411387 | NA | 1 |
| 3.230155132 | 0.546899161 | NA | 1 |
| 3.240402181 | -0.125198646 | NA | 1 |
| 3.230075669 | 0.449600924 | NA | 1 |
| 2.704607731 | -0.148368894 | NA | 1 |
| 3.237517038 | 0.06571355 | NA | 1 |
| 3.236847132 | 0.138607055 | NA | 1 |
| 3.232133338 | -0.058253782 | NA | 1 |

| | | | |
|---|---|---|---|
| 2.658289647 | -0.275240031 | NA | 1 |
| 3.240790319 | -0.067520141 | NA | 1 |
| 3.242585523 | -0.042412239 | NA | 1 |
| 3.241813728 | 0.000589006 | NA | 1 |
| 3.236189074 | 0.132537397 | NA | 1 |
| 2.050758047 | 0.713051385 | NA | 1 |
| 3.241424735 | 0.236145226 | NA | 1 |
| 3.236351641 | 0.007080008 | NA | 1 |
| 3.236341782 | -0.37951709 | NA | 1 |
| 3.243300074 | 0.039101088 | NA | 1 |
| 3.241117255 | -0.104642846 | NA | 1 |
| 3.229391642 | -0.133106134 | NA | 1 |
| 3.239335218 | -0.224442444 | NA | 1 |
| 3.234837594 | 0.352416405 | NA | 1 |
| 3.240510074 | -0.171579137 | NA | 1 |
| 2.711194816 | -0.181235902 | NA | 1 |
| 3.235129152 | 0.15351294 | NA | 1 |
| 3.235590591 | 0.035036321 | NA | 1 |
| 2.591835807 | -0.247610485 | NA | 1 |
| 3.238559984 | 0.501436938 | NA | 1 |
| 3.23744335 | 0.286354732 | NA | 1 |
| 3.236042914 | 0.299046161 | NA | 1 |
| 3.236843195 | 0.329153496 | NA | 1 |
| 3.239131142 | 0.165352569 | NA | 1 |
| 3.235140273 | 0.018893252 | NA | 1 |
| 3.236625485 | -0.231868538 | NA | 1 |
| 3.230075883 | -0.287080886 | NA | 1 |
| 2.629614317 | -0.513417107 | NA | 1 |
| 3.235466742 | -0.221114719 | NA | 1 |
| 3.236652153 | -0.184393619 | NA | 1 |
| 3.239587847 | -0.265192914 | NA | 1 |
| 3.229362365 | -0.296230332 | NA | 1 |
| 3.237569865 | -0.273081216 | NA | 1 |
| 3.239537278 | -0.248034585 | NA | 1 |
| 3.233232869 | 0.250350634 | NA | 1 |
| 3.238178932 | -0.049868064 | NA | 1 |
| 3.243586033 | 0.008839237 | NA | 1 |
| 3.242590483 | -0.019456521 | NA | 1 |
| 3.237458982 | -0.33227735 | NA | 1 |
| 3.239295054 | 0.050629152 | NA | 1 |
| 3.242271269 | -0.059436137 | NA | 1 |
| 3.235479472 | -0.712581076 | NA | 1 |
| 3.244751577 | 0.106217746 | NA | 1 |
| 3.231316577 | -0.442781564 | NA | 1 |
| 3.237198302 | 0.05209217 | NA | 1 |

| | | | |
|---|---|---|---|
| 3.240018009 | -0.170335765 | NA | 1 |
| 3.239935539 | -0.292476404 | NA | 1 |
| 1.931425588 | 1.154620927 | NA | 1 |
| 3.240785607 | 0.020203161 | NA | 1 |
| 3.244072142 | 0.146191522 | NA | 1 |
| 3.234814767 | -0.531511579 | NA | 1 |
| 3.2355347 | -0.0795079 | NA | 1 |
| 3.24110765 | 0.020190169 | NA | 1 |
| 3.233199102 | 0.203201547 | NA | 1 |
| 2.116689888 | 0.562639964 | NA | 1 |
| 3.241147402 | 0.094344441 | NA | 1 |
| 3.230929476 | -0.014144905 | NA | 1 |
| 2.708241501 | -0.208545769 | NA | 1 |
| 3.242091537 | -0.028925092 | NA | 1 |
| 3.231195895 | 0.271816814 | NA | 1 |
| 1.873845986 | 0.963662564 | NA | 1 |
| 3.237279774 | 0.261295827 | NA | 1 |
| 3.235511003 | -0.278825804 | NA | 1 |
| 3.234291946 | -0.2214556 | NA | 1 |
| 3.234167839 | -0.358257221 | NA | 1 |
| 3.235617836 | -0.355849498 | NA | 1 |
| 3.234410866 | 0.274494817 | NA | 1 |
| 3.237869783 | 0.268106953 | NA | 1 |
| 3.239547941 | 0.154900426 | NA | 1 |
| 3.237391965 | 0.669716026 | NA | 1 |
| 3.233607653 | 0.273824876 | NA | 1 |
| 3.23258899 | -0.262468172 | NA | 1 |
| 3.233362763 | -0.139318466 | NA | 1 |
| 3.236617354 | -0.370713698 | NA | 1 |
| 3.239295054 | 0.050629152 | NA | 1 |
| 3.234190501 | 0.456107593 | NA | 1 |
| 3.237835052 | 0.446102603 | NA | 1 |
| 3.234368551 | 0.176044123 | NA | 1 |
| 3.244480843 | -0.042242285 | NA | 1 |
| 3.238634226 | 0.312124568 | NA | 1 |
| 3.235886818 | 0.113058871 | NA | 1 |
| 3.235653693 | 0.385726006 | NA | 1 |
| 3.239032442 | 0.185284498 | NA | 1 |
| 3.228696575 | 0.363785722 | NA | 1 |
| 3.236804619 | 0.054914175 | NA | 1 |
| 3.236166336 | -0.035369134 | NA | 1 |
| 3.233389646 | 0.264738504 | NA | 1 |
| 3.236776045 | 0.2629737 | NA | 1 |
| 2.167413051 | -0.568555352 | NA | 1 |
| 3.238500045 | 0.197649302 | NA | 1 |

| | | | |
|---|---|---|---|
| 2.120478834 | 0.208804314 | NA | 1 |
| 1.089830884 | 0.228263592 | NA | 1 |
| 3.234197306 | -0.035197228 | NA | 1 |
| 3.236488222 | -0.17254296 | NA | 1 |
| 3.236027235 | 0.296863491 | NA | 1 |
| 3.233950775 | 0.423173054 | NA | 1 |
| 3.233620976 | -0.333735564 | NA | 1 |
| 3.231736571 | -0.503648685 | NA | 1 |
| 3.241953088 | -0.280484053 | NA | 1 |
| 3.236296491 | -0.451679282 | NA | 1 |
| 3.235924208 | 0.048380173 | NA | 1 |
| 3.232069255 | 0.009811556 | NA | 1 |
| 3.239598245 | 0.06091954 | NA | 1 |
| 0.589214209 | 1.0036321 | NA | 1 |
| 2.671111377 | 0.253681765 | NA | 1 |
| 3.243305098 | -0.091705066 | NA | 1 |
| 3.240448992 | 0.04229517 | NA | 1 |
| 3.236648741 | 0.037982588 | NA | 1 |
| 3.234249505 | -0.132880902 | NA | 1 |
| 3.236023509 | -0.26145734 | NA | 1 |
| 1.941462135 | -1.334625323 | NA | 1 |
| 3.238393646 | 0.004396146 | NA | 1 |
| 3.23298839 | 0.020805136 | NA | 1 |
| 3.237960838 | -0.539632945 | NA | 1 |
| 3.232676439 | -0.10760128 | NA | 1 |
| 3.233286372 | -0.22564709 | NA | 1 |
| 3.237857607 | 0.345541446 | NA | 1 |
| 1.070703376 | 0.396211975 | NA | 1 |
| 1.809816874 | 1.547052103 | NA | 1 |
| 3.237157174 | -0.04088011 | NA | 1 |
| 1.638035119 | -0.397686342 | NA | 1 |
| 3.232349557 | 0.116571803 | NA | 1 |
| 3.236580563 | 0.441095583 | NA | 1 |
| 3.241424735 | 0.236145226 | NA | 1 |
| 3.240574385 | 0.207213157 | NA | 1 |
| 3.239292414 | 0.328789754 | NA | 1 |
| 3.230843054 | 0.149544287 | NA | 1 |
| 3.238339234 | -0.003056735 | NA | 1 |
| 3.236727273 | -0.527185359 | NA | 1 |
| 3.242022579 | 0.029486064 | NA | 1 |
| 3.235661184 | -0.003694997 | NA | 1 |
| 3.236214693 | 0.167067231 | NA | 1 |
| 2.661024517 | 0.274642783 | NA | 1 |
| 3.232823437 | 0.304538974 | NA | 1 |
| 3.23935507 | -0.542440428 | NA | 1 |

| | | | |
|---|---|---|---|
| 3.235778585 | -0.300242857 | NA | 1 |
| 3.23975084 | 0.35458676 | NA | 1 |
| 2.639227937 | -0.537854407 | NA | 1 |
| 3.236579847 | -0.572208017 | NA | 1 |
| 3.235271751 | -0.292702775 | NA | 1 |
| 3.231133669 | -0.301686558 | NA | 1 |
| 3.235304066 | -0.105811145 | NA | 1 |
| 3.238863672 | -0.343313155 | NA | 1 |
| 3.233552438 | -0.210761692 | NA | 1 |
| 2.655794691 | -0.593378999 | NA | 1 |
| 2.058843642 | -0.527439327 | NA | 1 |
| 3.235842403 | 0.265963556 | NA | 1 |
| 3.238493716 | 0.802580321 | NA | 1 |
| 2.658172879 | -0.291194467 | NA | 1 |
| 3.232634673 | -0.226946178 | NA | 1 |
| 3.23275411 | 0.454830689 | NA | 1 |
| 3.237686682 | -0.473414252 | NA | 1 |
| 3.237375857 | -0.02350466 | NA | 1 |
| 3.234675955 | -0.096976327 | NA | 1 |
| 0.843154234 | 1.152936122 | NA | 1 |
| 3.228616856 | -0.311997138 | NA | 1 |
| 3.234862026 | 0.955690262 | NA | 1 |
| 3.229626039 | 0.768804048 | NA | 1 |
| 3.235821724 | 0.009489218 | NA | 1 |
| 3.240404491 | -0.241031388 | NA | 1 |
| 0.631574821 | 1.065215381 | NA | 1 |
| 3.238414295 | -0.621105639 | NA | 1 |
| 1.564905609 | -0.681048432 | NA | 1 |
| 3.242174492 | -0.263918753 | NA | 1 |
| 3.238896383 | 0.115464462 | NA | 1 |
| 2.693599609 | -0.527285915 | NA | 1 |
| 3.238928506 | 0.051972078 | NA | 1 |
| 3.236219904 | -0.123011336 | NA | 1 |
| 3.238019224 | 0.386765397 | NA | 1 |
| 3.235741306 | -0.083533058 | NA | 1 |
| 3.234484667 | -0.264576204 | NA | 1 |
| 2.028227096 | 0.669981212 | NA | 1 |
| 3.229111486 | 0.13151144 | NA | 1 |
| 3.243376783 | 0.020099324 | NA | 1 |
| 3.236299611 | -0.017986541 | NA | 1 |
| 3.233963361 | -0.228182099 | NA | 1 |
| 3.237122078 | 0.291704361 | NA | 1 |
| 3.23386402 | 0.080401667 | NA | 1 |
| 3.236902571 | 0.351589696 | NA | 1 |
| 3.235216361 | 0.296731076 | NA | 1 |

| | | | |
|---|---|---|---|
| 3.238750603 | 0.32331113 | NA | 1 |
| 2.687816319 | 0.259622674 | NA | 1 |
| 2.05726518 | 0.499394567 | NA | 1 |
| 3.238220842 | 0.052021117 | NA | 1 |
| 2.134745428 | -0.423410087 | NA | 1 |
| 3.24136355 | 0.333112034 | NA | 1 |
| 3.243345849 | -0.010698716 | NA | 1 |
| 3.232743957 | -0.901454833 | NA | 1 |
| 3.235720077 | 0.068961526 | NA | 1 |
| 3.234051902 | 0.342387683 | NA | 1 |
| 3.229317923 | 0.582569531 | NA | 1 |
| 3.231054876 | -0.291037455 | NA | 1 |
| 3.237705929 | 0.220165771 | NA | 1 |
| 3.233610404 | -0.038718788 | NA | 1 |
| 3.23491407 | -0.047523924 | NA | 1 |
| 3.229320662 | -0.358440186 | NA | 1 |
| 3.242892522 | -0.114926778 | NA | 1 |
| 3.232770502 | -0.195258611 | NA | 1 |
| 1.71648361 | -0.934168707 | NA | 1 |
| 3.237321224 | -0.322008187 | NA | 1 |
| 1.870809837 | 0.528927164 | NA | 1 |
| 3.226660715 | -0.234807588 | NA | 1 |
| 3.235797664 | -0.128543798 | NA | 1 |
| 3.239558108 | -0.169172816 | NA | 1 |
| 0.872260956 | -0.534558243 | NA | 1 |
| 3.233068753 | 0.201908426 | NA | 1 |
| 3.234386543 | 0.00737189 | NA | 1 |
| 3.232807136 | 0.197942549 | NA | 1 |
| 3.238014173 | -0.490126801 | NA | 1 |
| 3.239945797 | -0.234924123 | NA | 1 |
| 3.239070597 | -0.247316393 | NA | 1 |
| 2.018334357 | 0.898471106 | NA | 1 |
| 2.811113149 | -0.470413583 | NA | 1 |
| 3.236392529 | -0.752724877 | NA | 1 |
| 3.237817021 | -0.040869075 | NA | 1 |
| 3.234076769 | 0.015218518 | NA | 1 |
| 3.234343665 | 0.588256247 | NA | 1 |
| 3.245335872 | 0.105294654 | NA | 1 |
| 3.233582849 | 0.371273292 | NA | 1 |
| 3.236015657 | 0.581473316 | NA | 1 |
| 3.237095655 | 0.453036416 | NA | 1 |
| 1.666506737 | -0.522735454 | NA | 1 |
| 3.233553817 | -0.167898473 | NA | 1 |
| 1.024712412 | 1.349923243 | NA | 1 |
| 3.242322792 | -0.064867843 | NA | 1 |

| | | | |
| --- | --- | --- | --- |
| 3.235722414 | -0.248108853 | NA | 1 |
