## Supplementary material for "Ligand-receptor analysis reveals putative nerve-derived signals supporting axolotl limb regeneration": Table S4

| Ptn_B1 | GAGGAGGGCAGCAAACGGAACCAAGAGGCCGATGGCCAGGAGCCG |
| --- | --- |
| Ptn_B1 | CTACAACAGCCAGCACCAGGAAGAGTAGAAGAGTCTTCCTTTACG |
| Ptn_B1 | GAGGAGGGCAGCAAACGGAAGCTTCTCCTTCTTCACCGCCTCGGT |
| Ptn_B1 | AGTCTGCCTTCTTGACTTTCTTTTCTAGAAGAGTCTTCCTTTACG |
| Ptn_B1 | GAGGAGGGCAGCAAACGGAACGCATACACTCCACTGCCACTCCCC |
| Ptn_B1 | CAAGGCCGCAGTCACCGCTGGTCGCTAGAAGAGTCTTCCTTTACG |
| Ptn_B1 | GAGGAGGGCAGCAAACGGAATGCCGGTGCGCGTCCCTTCGCGCGT |
| Ptn_B1 | GGGTCTTCATCGTCTGCTTGCATTCTAGAAGAGTCTTCCTTTACG |
| Ptn_B1 | GAGGAGGGCAGCAAACGGAATCCAGTTGCAGGGGATTTTGCATTT |
| Ptn_B1 | ACTTGCACTCGGCTCCGAACTGTTTTAGAAGAGTCTTCCTTTACG |
| Ptn_B1 | GAGGAGGGCAGCAAACGGAACGCACTCTCCCCAAGCCTGGAACTG |
| Ptn_B1 | TGCGGACCTTTACTCCGGTTTCAGGTAGAAGAGTCTTCCTTTACG |
| Ptn_B1 | GAGGAGGGCAGCAAACGGAACGTGAAGGGCCCTCTTCAGGCTCCC |
| Ptn_B1 | TGCTGACAGTGTTCTGGCATTCGGCTAGAAGAGTCTTCCTTTACG |
| Ptn_B1 | GAGGAGGGCAGCAAACGGAAGCTCTCCTGCCTTCTTTCTTCTTTT |
| Ptn_B1 | CCTCAGCACTAATCCAGCATCTTTTTAGAAGAGTCTTCCTTTACG |
| Ptn_B1 | GAGGAGGGCAGCAAACGGAAGCTACTGCGAAGCCTGTTGCCCACC |
| Ptn_B1 | TGGTTAGCTGCTCCAGACAGGGCCATAGAAGAGTCTTCCTTTACG |
| Ptn_B1 | GAGGAGGGCAGCAAACGGAAAGGATATGCTCCTAGGTGGAAATAC |
| Ptn_B1 | ATTCTATCGTTGACCTATAAATATCTAGAAGAGTCTTCCTTTACG |
| Ptn_B1 | GAGGAGGGCAGCAAACGGAAGGTTTATACATCTCAAAATTATTAA |
| Ptn_B1 | TTATTTAAAAGGACTAACACGATGATAGAAGAGTCTTCCTTTACG |
| Ptn_B1 | GAGGAGGGCAGCAAACGGAAGGCTCCCACTCAAATTGATTGAATA |
| Ptn_B1 | AGTTCCCTTCCTGAAAACAAAGAAATAGAAGAGTCTTCCTTTACG |
| Ptn_B1 | GAGGAGGGCAGCAAACGGAAAGTGGGCACAAATTAATATCTGATG |
| Ptn_B1 | AACAAACAGTCTCATGTTTACAATATAGAAGAGTCTTCCTTTACG |
| Ptn_B1 | GAGGAGGGCAGCAAACGGAAGAAGTGCCACAGCGCATGCGCACAC |
| Ptn_B1 | ATATGCATATAGACCCATCCCATTTTAGAAGAGTCTTCCTTTACG |
| Ptn_B1 | GAGGAGGGCAGCAAACGGAACATATCAGACTCTGACAGCCCTTCA |
| Ptn_B1 | CACACCCACACACAAACACAGACCCTAGAAGAGTCTTCCTTTACG |
| Ptn_B1 | GAGGAGGGCAGCAAACGGAAGAAACTCCCTTATTCTGATTGTTTT |
| Ptn_B1 | TGCCATTCCGCTAGCGCATGAATGATAGAAGAGTCTTCCTTTACG |
| Ptn_B1 | GAGGAGGGCAGCAAACGGAACAAGTGGACACACACACGCAAACAC |
| Ptn_B1 | GTCCAGGTGCAAGACACACCCACACTAGAAGAGTCTTCCTTTACG |
| Ptn_B1 | GAGGAGGGCAGCAAACGGAAATGCAGGCAGAATGTCTGGCTGTGG |
| Ptn_B1 | AGCAGCCAAAGCCAGATCAGAACATTAGAAGAGTCTTCCTTTACG |
| Ptn_B1 | GAGGAGGGCAGCAAACGGAAGCTGTGTTCTCACATAAAGATGTCG |
| Ptn_B1 | GGAGTGTTTTAGGCACAACATAGACTAGAAGAGTCTTCCTTTACG |
| Ptn_B1 | GAGGAGGGCAGCAAACGGAAGTGTTTGTGCGTGCACGCGTGTCTG |
| Ptn_B1 | GCATGTTTGTGTTAGGATGACAAATTAGAAGAGTCTTCCTTTACG |
| Ptn_B1 | GAGGAGGGCAGCAAACGGAAGTGTTCAGGACAAAGCATTGGGGTT |
| Ptn_B1 | AGATTGGCTTATGCATGGCAGCTCATAGAAGAGTCTTCCTTTACG |
| Ptn_B1 | GAGGAGGGCAGCAAACGGAATGTGAGTGTGAGCTAGCTAGACTGC |
| Ptn_B1 | AGAACTCAGATAATTAGATCTTTTGTAGAAGAGTCTTCCTTTACG |
| Ptn_B1 | GAGGAGGGCAGCAAACGGAATGAGTTGTGTGTGTTCACATGTACC |
| Ptn_B1 | CCAACGCTGACATCAGAGAATGACTTAGAAGAGTCTTCCTTTACG |
| Ptn_B1 | GAGGAGGGCAGCAAACGGAACAACACAACATGTGTGAATGTGTTC |
| Ptn_B1 | CACGAGCTGTTTGAGTTTAGAGTGTTAGAAGAGTCTTCCTTTACG |
| Ptn_B1 | GAGGAGGGCAGCAAACGGAAATGCATCTGACATTAGGGAACAAAA |
| Ptn_B1 | ATGCAGATAGACCACGTAGTTTCAATAGAAGAGTCTTCCTTTACG |
| Ptn_B1 | GAGGAGGGCAGCAAACGGAAATTGTATTAATCACCTGTTCTGACT |
| Ptn_B1 | TGCCAGTGGTAATTTATACATTACATAGAAGAGTCTTCCTTTACG |
| Ptn_B1 | GAGGAGGGCAGCAAACGGAAATGGACAGCCCTTAAGAATGTCAAC |
| Ptn_B1 | GTCCTGTCCAGCACCACTGTAGAAGTAGAAGAGTCTTCCTTTACG |
| Ptn_B1 | GAGGAGGGCAGCAAACGGAAGCCAGGAGTGAGGCACGTGGTATTT |
| Ptn_B1 | AAGTCACAGAGCAAGTGTAGACAGATAGAAGAGTCTTCCTTTACG |
| Ptn_B1 | GAGGAGGGCAGCAAACGGAATGAGCACAGAGAATGTCATAGAGGC |
| Ptn_B1 | CCCGCTTCTAGCTGAGGGTGTGAGGTAGAAGAGTCTTCCTTTACG |
| Ptn_B1 | GAGGAGGGCAGCAAACGGAATGTATTTCCGCAGCACAATAACAGT |
| Ptn_B1 | TGATACCTGAGGTACCACAGAGCCTTAGAAGAGTCTTCCTTTACG |
| Ptn_B1 | GAGGAGGGCAGCAAACGGAATTTCTTCAGGTAACCCATTGCTTGG |
| Ptn_B1 | CCACAGAGAGGTTTTCTATACTGTGTAGAAGAGTCTTCCTTTACG |
| Ptn_B1 | GAGGAGGGCAGCAAACGGAATTCCACCACTGTTTTGATTGGCTTG |
| Ptn_B1 | ATTGATGTTGACACTGATATTGATTTAGAAGAGTCTTCCTTTACG |
| Ptn_B1 | GAGGAGGGCAGCAAACGGAAGGGCATCATTCTGCACTCATCCACC |
| Ptn_B1 | CAAAACAAAATGGCTGACAAGCTTGTAGAAGAGTCTTCCTTTACG |
| Ptn_B1 | GAGGAGGGCAGCAAACGGAAAATGAGCTTTACCAGATCTTATACT |
| Ptn_B1 | AGTTGCGAATGGAGTTCATCTTATCTAGAAGAGTCTTCCTTTACG |
| Ptn_B1 | GAGGAGGGCAGCAAACGGAAGACGTCTGGACTAATTATGAGCACA |
| Ptn_B1 | TTGAGGGTAATAAATCGCCTCACGTTAGAAGAGTCTTCCTTTACG |
| Ptn_B1 | GAGGAGGGCAGCAAACGGAAAACTTTTGTGAAATACTTGAGCCAA |
| Ptn_B1 | CTGTGACCTACAGGGGCAGTTTTGATAGAAGAGTCTTCCTTTACG |
| Ptn_B1 | GAGGAGGGCAGCAAACGGAAGGGGAGTGGGACAAGGATGGAATCA |
| Ptn_B1 | TGCTACCAGACCTTGAGAAGGGACCTAGAAGAGTCTTCCTTTACG |
| Ptn_B1 | GAGGAGGGCAGCAAACGGAATGCTGATTGGAATAAATGATGTTGG |
| Ptn_B1 | TGAGGAGAATGGATGGCCTTCGGTTTAGAAGAGTCTTCCTTTACG |
| Ptn_B1 | GAGGAGGGCAGCAAACGGAACACATCATAAAGTGATAGGGCCAGT |
| Ptn_B1 | TTGGTCAAGGTAAAGGTCATTGAAGTAGAAGAGTCTTCCTTTACG |
| Ptn_B1 | GAGGAGGGCAGCAAACGGAAAAGTGTTTGGAGCAATGATGGAAAA |
| Ptn_B1 | AATAGGTACTTTGAAGTGATCCTCATAGAAGAGTCTTCCTTTACG |
| Ptn_B1 | GAGGAGGGCAGCAAACGGAAAAGTCCATATTTTAGTGTCTGGGCA |
| Ptn_B1 | GGTTTATGGGCAGCGTATTGAATACTAGAAGAGTCTTCCTTTACG |
| Ptn_B1 | GAGGAGGGCAGCAAACGGAATTATTCAAAACAAAGGCTCATCAGT |
| Ptn_B1 | GTGTTTTATGAAGTAGTTGGGCCAATAGAAGAGTCTTCCTTTACG |
| Ptn_B1 | GAGGAGGGCAGCAAACGGAACAGTCATGCAATTAAGTACAATTCA |
| Ptn_B1 | CAGAGGAAAGCTGAGAAGTGTTTGGTAGAAGAGTCTTCCTTTACG |
| Ptn_B1 | GAGGAGGGCAGCAAACGGAAATCGTTAGGAACAATGAGGAGGAGA |
| Ptn_B1 | GTTGAGGGAAACAAAGGCAACTGAATAGAAGAGTCTTCCTTTACG |
| Ptn_B1 | GAGGAGGGCAGCAAACGGAAGGGAAACTCGTGAGGTGCTTAGGAA |
| Ptn_B1 | ATATGGGCCAATGATGGAACGAATGTAGAAGAGTCTTCCTTTACG |
| Ptn_B1 | GAGGAGGGCAGCAAACGGAACTCTGATCAGACCAACATTGTAAAA |
| Ptn_B1 | CAAAGATGAGGAGAATGAAAGTCCATAGAAGAGTCTTCCTTTACG |
| Ptn_B1 | GAGGAGGGCAGCAAACGGAATGAAGGGCAGCTGGAGCATTCTTCA |
| Ptn_B1 | TGGGTGTCTGGTCAATGACGAGGAGTAGAAGAGTCTTCCTTTACG |
| Ptn_B1 | GAGGAGGGCAGCAAACGGAATAGACAGGAGAATAAAGGTCAACTC |
| Ptn_B1 | AATGAGCTAAATAAGTGTTTGTGGCTAGAAGAGTCTTCCTTTACG |
| Ptn_B1 | GAGGAGGGCAGCAAACGGAAGCCTACTTGTGAATTTTCCAAGCCA |
| Ptn_B1 | GCTCTTCCCAATAATATTGAAAACATAGAAGAGTCTTCCTTTACG |
| Ptn_B1 | GAGGAGGGCAGCAAACGGAATGCAGGATGAACAATCGTTTACAAT |
| Ptn_B1 | GATTGTTTGGGGAAATGATGTATTGTAGAAGAGTCTTCCTTTACG |
| Ptn_B1 | GAGGAGGGCAGCAAACGGAAGATGGAAAGAAAACAAAGGGGTTAC |
| Ptn_B1 | AACCACATGTGTAGCCTACACACTATAGAAGAGTCTTCCTTTACG |
| Ptn_B1 | GAGGAGGGCAGCAAACGGAACTAAGGCTCATGGCACGGTGAGGAA |
| Ptn_B1 | TCTATTTCATGAACCAGGAGCTGATTAGAAGAGTCTTCCTTTACG |
| Ptn_B1 | GAGGAGGGCAGCAAACGGAATACGGTAGAGTGTCAAATCTGATTG |
| Ptn_B1 | TGAGACTTCAGAAAGAAAGGGTTAATAGAAGAGTCTTCCTTTACG |
| Ptn_B1 | GAGGAGGGCAGCAAACGGAATCCCATGGGCCTGGCCACATGTCCT |
| Ptn_B1 | AACATATACTGGTTTTACCTCAGGGTAGAAGAGTCTTCCTTTACG |
| Ptn_B1 | GAGGAGGGCAGCAAACGGAACCCATACGTTGACACATGACTGGGG |
| Ptn_B1 | AATACAGCAGATATTAAAACTACCATAGAAGAGTCTTCCTTTACG |

| Tubb3_B3 | gTCCCTgCCTCTATATCTTTCTCACACTCCTTTCTCACCACATCC |
| --- | --- |
| Tubb3_B3 | CTGAAATCCTTGAAGGCAGTCGCAGTTCCACTCAACTTTAACCCg |
| Tubb3_B3 | gTCCCTgCCTCTATATCTTTGTGCCCATTCCGGAGCCAGTGCCCC |
| Tubb3_B3 | TCTTCTCGGACTTTACTGATCAGGATTCCACTCAACTTTAACCCg |
| Tubb3_B3 | gTCCCTgCCTCTATATCTTTAACGTGTTCATGATACGGTCGGGGT |
| Tubb3_B3 | GACACCTTTGGCGAGGGCACGACGCTTCCACTCAACTTTAACCCg |
| Tubb3_B3 | gTCCCTgCCTCTATATCTTTGCGTTGTAGGGCTCCACCACGGTGT |
| Tubb3_B3 | TCAACAAGTTGGTGAATCGAGAGTGTTCCACTCAACTTTAACCCg |
| Tubb3_B3 | gTCCCTgCCTCTATATCTTTTCAATGCAGTAGGTCTCATCTGTGT |
| Tubb3_B3 | AAACAGATGTCATACAAGGCTTCATTTCCACTCAACTTTAACCCg |
| Tubb3_B3 | gTCCCTgCCTCTATATCTTTGTAGGGGTGGCCAGTTTGAGGGTTC |
| Tubb3_B3 | GACACAAGGTGGTTGAGGTCCCCGTTTCCACTCAACTTTAACCCg |
| Tubb3_B3 | gTCCCTgCCTCTATATCTTTGAGGTGGTGACTCCGCTCATTGTGG |
| Tubb3_B3 | GCATTGAGTTGACCTGGGAACCTCATTCCACTCAACTTTAACCCg |
| Tubb3_B3 | gTCCCTgCCTCTATATCTTTGTTGGCTTCCGCGTGCAGTGAGGGG |
| Tubb3_B3 | GTTCGGGAACAGTCAGGGCTCTGTATTCCACTCAACTTTAACCCg |
| Tubb3_B3 | gTCCCTgCCTCTATATCTTTCAGTGGCTACGGTGAGGTAGCGGCC |
| Tubb3_B3 | CCTTCATGGACATGCGTCCCCGGAATTCCACTCAACTTTAACCCg |
| Tubb3_B3 | gTCCCTgCCTCTATATCTTTGGAAGACATTTTGAGGCCCCTGGGG |
| Tubb3_B3 | GATGGCGGTGCTGTTGCCAATGAAGTTCCACTCAACTTTAACCCg |
| Tubb3_B3 | gTCCCTgCCTCTATATCTTTCTCCGAGATGCGCTTGAACAGTTCC |
| Tubb3_B3 | TTTGCGTCGGAACATGGCAGTGAATTTCCACTCAACTTTAACCCg |
| Tubb3_B3 | gTCCCTgCCTCTATATCTTTATACATTTCGCCTTCTTCTTCGGCA |
| Tubb3_B3 | GGCCTCGGACTCCTCCTCGTCGTCTTTCCACTCAACTTTAACCCg |
| Tubb3_B3 | gTCCCTgCCTCTATATCTTTATGAGTTGGTCTTCACTTGCCGCCT |
| Tubb3_B3 | TTAAGAAATGCCTGAGACACTAACGTTCCACTCAACTTTAACCCg |
| Tubb3_B3 | gTCCCTgCCTCTATATCTTTTGATAGCTGATGATATATCCTGTTG |
| Tubb3_B3 | TAGCGACGACAAAGGACTTCTTGGATTCCACTCAACTTTAACCCg |
| Tubb3_B3 | gTCCCTgCCTCTATATCTTTCTATGGTCTAGTTTTCAGCTAAATG |
| Tubb3_B3 | CCACGCCAAACCATAGGCGGTATGATTCCACTCAACTTTAACCCg |
| Tubb3_B3 | gTCCCTgCCTCTATATCTTTACAATCTATTTGTTCGAGGCTAAAA |
| Tubb3_B3 | AATGGCAGAAACAAGAAAAGATTCTTTCCACTCAACTTTAACCCg |
| Tubb3_B3 | gTCCCTgCCTCTATATCTTTCACCAACTGGGCAGCGGAATATTTT |
| Tubb3_B3 | TAATCAGATAAGAAACTTCCAGAGTTTCCACTCAACTTTAACCCg |
| Tubb3_B3 | gTCCCTgCCTCTATATCTTTAGCAAGCAAATTTCCTGTAGAAAGG |
| Tubb3_B3 | CGTTGAAGATGTCCTCCAGTTTTGCTTCCACTCAACTTTAACCCg |
| Tubb3_B3 | gTCCCTgCCTCTATATCTTTAACCTCTGGCAGCCAAAGAGCCTTC |
| Tubb3_B3 | CGCTGCGCTAACGAAGCTCTGCACGTTCCACTCAACTTTAACCCg |
| Tubb3_B3 | gTCCCTgCCTCTATATCTTTGTTTCCGCTGGGGTCTATTCCGTGC |
| Tubb3_B3 | CAGCTGCAGGTCCGAGTCTCCCACATTCCACTCAACTTTAACCCg |

| Ptprz_B1 | gAggAgggCAgCAAACggAAGGCCAGCAAGAAAGCAACCCCGGAT |
| --- | --- |
| Ptprz_B1 | CCACTTGACAGATGATGAAGAGCTGTAgAAgAgTCTTCCTTTACg |
| Ptprz_B1 | gAggAgggCAgCAAACggAAGATGTCTATAGTAACCATTCACCAA |
| Ptprz_B1 | AGTCAATCTCTTCAATCAGTCTCCGTAgAAgAgTCTTCCTTTACg |
| Ptprz_B1 | gAggAgggCAgCAAACggAAGGCACTGTTGCATGCTGGATATTTT |
| Ptprz_B1 | CTCATCAATGTTGATTGGGGACTGTTAgAAgAgTCTTCCTTTACg |
| Ptprz_B1 | gAggAgggCAgCAAACggAAAAAGTTCACATTCACTTGCGTGAGA |
| Ptprz_B1 | TTCCCAGCCCTGAAAGTCTAGTTTTTAgAAgAgTCTTCCTTTACg |
| Ptprz_B1 | gAggAgggCAgCAAACggAATATGATTGTATCCACAGAAGATTCC |
| Ptprz_B1 | AATTTCCACTGTTTTGCCAGTGTTGTAgAAgAgTCTTCCTTTACg |
| Ptprz_B1 | gAggAgggCAgCAAACggAACGCGAGCAGGTAGTCATTCTTCAGA |
| Ptprz_B1 | TTTATAGACTGAGTCCAGGGCACCTTAgAAgAgTCTTCCTTTACg |
| Ptprz_B1 | gAggAgggCAgCAAACggAATCCCCAGTGAAAAGTGATCTTGCTG |
| Ptprz_B1 | TGACCCATCAGAAGCAGCATTGCATTAgAAgAgTCTTCCTTTACg |
| Ptprz_B1 | gAggAgggCAgCAAACggAAAAATTTCCGTCCGTCCAAGCTGTGC |
| Ptprz_B1 | ATAGCAATAGATTTGCATCTCAAGTTAgAAgAgTCTTCCTTTACg |
| Ptprz_B1 | gAggAgggCAgCAAACggAATCTTGTACTGCCTCCTCAACATTTT |
| Ptprz_B1 | ATGGCTAAAGCTTTTATCTTTCCATTAgAAgAgTCTTCCTTTACg |
| Ptprz_B1 | gAggAgggCAgCAAACggAATTATCTTCCGGGCCAATCTCAAACA |
| Ptprz_B1 | CCTTCGATAATTGCACTGTATTCCGTAgAAgAgTCTTCCTTTACg |
| Ptprz_B1 | gAggAgggCAgCAAACggAATTTCCAAAGCGTCCCACATTGTCTA |
| Ptprz_B1 | AAAATAAATGGTTCCAATGTTGCCTTAgAAgAgTCTTCCTTTACg |
| Ptprz_B1 | gAggAgggCAgCAAACggAATCTGTGTAATTTGGCAGTAGATTAT |
| Ptprz_B1 | AGTGATCCATTGTAGGTAAAATATTTAgAAgAgTCTTCCTTTACg |
| Ptprz_B1 | gAggAgggCAgCAAACggAAACATTTTCTGTGCAGGGAGGTGATG |
| Ptprz_B1 | ACAGTATCTTTAAATACAATCCATTTAgAAgAgTCTTCCTTTACg |
| Ptprz_B1 | gAggAgggCAgCAAACggAAAATTCCAGCTGAATTTCCGAGATCT |
| Ptprz_B1 | TGCTGCATTGTCAGCACTTCACAGATAgAAgAgTCTTCCTTTACg |
| Ptprz_B1 | gAggAgggCAgCAAACggAATAATCCATTAGCACGACATAGCCGG |
| Ptprz_B1 | TGCTGTTCCCTGAAGTTGTTCTGTATAgAAgAgTCTTCCTTTACg |
| Ptprz_B1 | gAggAgggCAgCAAACggAAGAAAACACCTGCCCCAAGAACTGGT |
| Ptprz_B1 | TGTATTTCTTCCTTTCCAGTGTAAGTAgAAgAgTCTTCCTTTACg |
| Ptprz_B1 | gAggAgggCAgCAAACggAATCTGCTTCCGAACTGCAAACTGTTT |
| Ptprz_B1 | TAGTTCTTTGGATCAGCTTGGACATTAgAAgAgTCTTCCTTTACg |
| Ptprz_B1 | gAggAgggCAgCAAACggAACGGTCCCAGGTGACAAGAAGGCTGC |
| Ptprz_B1 | ATCACTGCATCGTACACGACTCGAGTAgAAgAgTCTTCCTTTACg |
| Ptprz_B1 | gAggAgggCAgCAAACggAATGCTGATAAAACACAGCAAATTTAT |
| Ptprz_B1 | TGTTTGATCTGGTCTTCACCATCCATAgAAgAgTCTTCCTTTACg |
| Ptprz_B1 | gAggAgggCAgCAAACggAATCCTGATAGCCATCCGTCAGAAATT |
| Ptprz_B1 | AACATGTCATTAAGAATAGCACCCATAgAAgAgTCTTCCTTTACg |
| Ptprz_B1 | gAggAgggCAgCAAACggAAACCTGGAGAACATAACTTGTGTTCG |
| Ptprz_B1 | TAGAGACCGTTGGTGCATATGGACATAgAAgAgTCTTCCTTTACg |
| Ptprz_B1 | gAggAgggCAgCAAACggAAACAATCACTTGGTCGCTGTACTTCC |
| Ptprz_B1 | ATGTCTGGATCATCCAACGGCATGTTAgAAgAgTCTTCCTTTACg |
| Ptprz_B1 | gAggAgggCAgCAAACggAACGTCTGCTTCTTCCAAATCAGAAAA |
| Ptprz_B1 | CAAGGATTTCATCCTCGATTATGTCTAgAAgAgTCTTCCTTTACg |
| Ptprz_B1 | gAggAgggCAgCAAACggAATTGCGTCATTGTCTTCATGCTCTTC |
| Ptprz_B1 | GGTTTTCAGCAATGTCGATGGAGCCTAgAAgAgTCTTCCTTTACg |
| Ptprz_B1 | gAggAgggCAgCAAACggAATATACTAGATGCTGTCCCCACTTTT |
| Ptprz_B1 | TCCATTTGCATATGCCGTGGTCAGATAgAAgAgTCTTCCTTTACg |
| Ptprz_B1 | gAggAgggCAgCAAACggAAAACCTCACCCTCGGCATGCACGGTT |
| Ptprz_B1 | AGATGTAGGGTGCGCGCCTCCTTCCTAgAAgAgTCTTCCTTTACg |
| Ptprz_B1 | gAggAgggCAgCAAACggAAATGATCTTCATTTTCAACTTTATCC |
| Ptprz_B1 | ATCGGAATCAAGATGATCAGCATTCTAgAAgAgTCTTCCTTTACg |
| Ptprz_B1 | gAggAgggCAgCAAACggAAAGTGTCGAGTGATTTGATCATCTGC |
| Ptprz_B1 | TACATCCTGGCTTGTGGGAGTTGCTTAgAAgAgTCTTCCTTTACg |
| Ptprz_B1 | gAggAgggCAgCAAACggAACTCAAGTCGTTCATGGCCTCCAGCT |
| Ptprz_B1 | AATATCCTCAGCTGGGAAAGAGGCATAgAAgAgTCTTCCTTTACg |
| Ptprz_B1 | gAggAgggCAgCAAACggAACAGTACAGCATGCGCCTCATCTTTA |
| Ptprz_B1 | GGTGGTAATTTCCTGACCTTCAGTTTAgAAgAgTCTTCCTTTACg |
| Ptprz_B1 | gAggAgggCAgCAAACggAATGCTGGTAAAGATTCTCTTGGCACA |
| Ptprz_B1 | GTCATTGGTTTGATCAGGCCAATTATAgAAgAgTCTTCCTTTACg |
| Ptprz_B1 | gAggAgggCAgCAAACggAAGGCGGTGGGAGTAACATCTAATGGG |
| Ptprz_B1 | TTTATCCTGAGCAAACTGCGTAGGATAgAAgAgTCTTCCTTTACg |
| Ptprz_B1 | gAggAgggCAgCAAACggAAAGAAAGAGGCTCCTCCAGGTGGGAG |
| Ptprz_B1 | ACTCATTCTTGTGTTTGGATTTTGTTAgAAgAgTCTTCCTTTACg |
| Ptprz_B1 | gAggAgggCAgCAAACggAATTCTCTAGAGTAACCTTGGGTGGCA |
| Ptprz_B1 | TCTAGGTGAGGCTAGCTCCTTAGCATAgAAgAgTCTTCCTTTACg |
| Ptprz_B1 | gAggAgggCAgCAAACggAAGCCAGCATCCATCCTGGACTCCTCC |
| Ptprz_B1 | TTCATTCTTAATACCATCAAATACATAgAAgAgTCTTCCTTTACg |
| Ptprz_B1 | gAggAgggCAgCAAACggAAATCTGATGAAGCAGTGAACCTAGCA |
| Ptprz_B1 | GTGGTAATTTTCATTCAGCTGCACGTAgAAgAgTCTTCCTTTACg |
| Ptprz_B1 | gAggAgggCAgCAAACggAAAACCGATCCCTCAATATTAGTAACA |
| Ptprz_B1 | AGAACCGCCCGTATAAATTGTGGCATAgAAgAgTCTTCCTTTACg |

| Sdc1_B1 | gAggAgggCAgCAAACggAACGCGTCATTTGCGAAGGCCACTGCG |
| --- | --- |
| Sdc1_B1 | ATCTTGGTCACCAGGTGGAAGATGCTAgAAgAgTCTTCCTTTACg |
| Sdc1_B1 | gAggAgggCAgCAAACggAAGAACATGTCTTCATCGTCGCCAGAA |
| Sdc1_B1 | AGGCGAGGGCTCAAACCCAGAGCCATAgAAgAgTCTTCCTTTACg |
| Sdc1_B1 | gAggAgggCAgCAAACggAAGTTACTGACATCGACCCACTTTTCA |
| Sdc1_B1 | CAAATTAGAGTCCGTGGGTTTCTCTTAgAAgAgTCTTCCTTTACg |
| Sdc1_B1 | gAggAgggCAgCAAACggAATGTAGCTGCTGACGTTGGAACAGAC |
| Sdc1_B1 | TCCCATGACTACCGGATGCTGGTTCTAgAAgAgTCTTCCTTTACg |
| Sdc1_B1 | gAggAgggCAgCAAACggAAAGATTCCATTTCCTCAGCACTTTGT |
| Sdc1_B1 | CACAGCCCTGGTTGTGGGCACCGTTTAgAAgAgTCTTCCTTTACg |
| Sdc1_B1 | gAggAgggCAgCAAACggAAAGGACCCATTATGGGAATCTCAGTC |
| Sdc1_B1 | AACTAGGATCTGGTCAAGCTCCTCCTAgAAgAgTCTTCCTTTACg |
| Sdc1_B1 | gAggAgggCAgCAAACggAAGCTGTGCTCTCTTCGGTTCCGTTTT |
| Sdc1_B1 | GGCAAACTGGTTGGGGCAAGAAAGATAgAAgAgTCTTCCTTTACg |
| Sdc1_B1 | gAggAgggCAgCAAACggAAATCTTAACAGAGTAAGGCTGAACTG |
| Sdc1_B1 | ACTGGATCAATGACATGCAGTGTGGTAgAAgAgTCTTCCTTTACg |
| Sdc1_B1 | gAggAgggCAgCAAACggAAGTTGCTTCTTGAGGAACATGGTGCA |
| Sdc1_B1 | GTGGCTTGTGTTGTACTGGCTGCAGTAgAAgAgTCTTCCTTTACg |
| Sdc1_B1 | gAggAgggCAgCAAACggAATCCTTGTGGGCATGTGGCACTAGAT |
| Sdc1_B1 | TCAATGGCCTCAGTGGTACTGGTAGTAgAAgAgTCTTCCTTTACg |
| Sdc1_B1 | gAggAgggCAgCAAACggAATGGTGGTGGTGGTGAGTTGGTGTAG |
| Sdc1_B1 | TGACCATGATGATGACCATGATGATTAgAAgAgTCTTCCTTTACg |
| Sdc1_B1 | gAggAgggCAgCAAACggAATTGGAATGAGTCGTTACTTCGTGAT |
| Sdc1_B1 | ACATGTGGTTCAGTGGCTTCCGTTGTAgAAgAgTCTTCCTTTACg |
| Sdc1_B1 | gAggAgggCAgCAAACggAACTGGTTGCTGGATGGTGAACATGAT |
| Sdc1_B1 | TCAATGGGGCTGGTTGCACTTGTGGTAgAAgAgTCTTCCTTTACg |
| Sdc1_B1 | gAggAgggCAgCAAACggAACGGCCATGACCGTGGTGCACCTGTG |
| Sdc1_B1 | TTGGGCGCATCTGGATGAGGTACGTTAgAAgAgTCTTCCTTTACg |
| Sdc1_B1 | gAggAgggCAgCAAACggAATCTGGGACAACAGCAATAACCGTAG |
| Sdc1_B1 | AACAGGTTCGCATCTTTGGTGGTGATAgAAgAgTCTTCCTTTACg |
| Sdc1_B1 | gAggAgggCAgCAAACggAAGTTTCCTCATTGATCGGGTCTTCTT |
| Sdc1_B1 | TCGTCGTGGTAGGAAGCAGCAGTTGTAgAAgAgTCTTCCTTTACg |
| Sdc1_B1 | gAggAgggCAgCAAACggAAATCACCACAGGGAAGTTAGTTTGGC |
| Sdc1_B1 | CTCTCGGTTTCTGGTTCGCCCTCCGTAgAAgAgTCTTCCTTTACg |
| Sdc1_B1 | gAggAgggCAgCAAACggAAGATCCTTCAACGTCTGCAGGGTCTG |
| Sdc1_B1 | AAGTCAGTCTCTTCCGTGGTTTCTGTAgAAgAgTCTTCCTTTACg |
| Sdc1_B1 | gAggAgggCAgCAAACggAACCTTCGTGGACGACTGGTTCAAGGA |
| Sdc1_B1 | GCGGCATTCACAGTCCCTGCAGCTTTAgAAgAgTCTTCCTTTACg |
| Sdc1_B1 | gAggAgggCAgCAAACggAACCGCAATGACTGCTGCCAAGACCCC |
| Sdc1_B1 | TGGCAAACAGTAGCCCAGCTACACCTAgAAgAgTCTTCCTTTACg |
| Sdc1_B1 | gAggAgggCAgCAAACggAAGGTACAGCATAAAGCCTACGAGGCA |
| Sdc1_B1 | AGCTTCCTTCGTCTTTCTTCTTCATTAgAAgAgTCTTCCTTTACg |
| Sdc1_B1 | gAggAgggCAgCAAACggAATGGTCTGCTTAGTTTCTTCCAAGCA |
| Sdc1_B1 | GCTTAATGGGCTTTTCGTACCCTCCTAgAAgAgTCTTCCTTTACg |
| Sdc1_B1 | gAggAgggCAgCAAACggAATTGGGGCTTACGCATAGAACTCTTC |
| Sdc1_B1 | AAGAAGTCTTGTTTAAAGGAGGCCTTAgAAgAgTCTTCCTTTACg |
| Sdc1_B1 | gAggAgggCAgCAAACggAACAGAATATCAACATAATAAAACAAA |
| Sdc1_B1 | GGCAGAGGTTAGGCGTTGCCACACATAgAAgAgTCTTCCTTTACg |
| Sdc1_B1 | gAggAgggCAgCAAACggAATATGCTGAAGATATCCAGTGGTTTT |
| Sdc1_B1 | AGCCCGCAACAAACAATCCAAATCTTAgAAgAgTCTTCCTTTACg |
| Sdc1_B1 | gAggAgggCAgCAAACggAACCCAAGTCTTTGGGTGTTCAACTAG |
| Sdc1_B1 | AGATGAACGATAGCAGGAGACCTTGTAgAAgAgTCTTCCTTTACg |
| Sdc1_B1 | gAggAgggCAgCAAACggAATCAAAATGCAAATGTTCTCCTCCCC |
| Sdc1_B1 | GTCTTCAACCCTTGAGGTTTTCTAATAgAAgAgTCTTCCTTTACg |
| Sdc1_B1 | gAggAgggCAgCAAACggAAAAGGCCAAGTAACAACGTGAAGCAT |
| Sdc1_B1 | AAAGCCAACCAGACAATGGGGACACTAgAAgAgTCTTCCTTTACg |
| Sdc1_B1 | gAggAgggCAgCAAACggAATACTATCCTAATATATACAGATGTG |
| Sdc1_B1 | TAGTACAGGTCCACGACTAGTCTTCTAgAAgAgTCTTCCTTTACg |
| Sdc1_B1 | gAggAgggCAgCAAACggAATAATCATGGCAGCTACTCAGCGGTA |
| Sdc1_B1 | CTCTGTGGTATTTGCTATTAAGTGCTAgAAgAgTCTTCCTTTACg |
| Sdc1_B1 | gAggAgggCAgCAAACggAAGCTCAAGCTATACGCGCACAATTAG |
| Sdc1_B1 | TCCAACTAGCATGGTTTCATTGGTTTAgAAgAgTCTTCCTTTACg |
| Sdc1_B1 | gAggAgggCAgCAAACggAAAAGGACAGAGTTCACGGTTTGCATT |
| Sdc1_B1 | CGCCTACAAATATCGCTCTAAATTTTAgAAgAgTCTTCCTTTACg |
| Sdc1_B1 | gAggAgggCAgCAAACggAAAATTTGCACTTGTGTCGCGTTCCTG |
| Sdc1_B1 | AAATAGCATACAAAGCATGCAGTGCTAgAAgAgTCTTCCTTTACg |
| Sdc1_B1 | gAggAgggCAgCAAACggAAATTTGTTGGTGGAACGTTACCAGGA |
| Sdc1_B1 | TCATTGCAATGATCCGAGAGTCTTTTAgAAgAgTCTTCCTTTACg |
| Sdc1_B1 | gAggAgggCAgCAAACggAATGAATATTTGGCAGCAGTCCTTTGA |
| Sdc1_B1 | ATACAGACAAGCCAGGGACAACGTTTAgAAgAgTCTTCCTTTACg |
| Sdc1_B1 | gAggAgggCAgCAAACggAAGCTGTATAAAGACAGAAGAGTACGA |
| Sdc1_B1 | CTCATGGGCATTTCTTAATATGTACTAgAAgAgTCTTCCTTTACg |
| Sdc1_B1 | gAggAgggCAgCAAACggAAGTAACAAAGGGAATGGATTAGAAAA |
| Sdc1_B1 | CCAGTCATTAGGGTTGGCATGCTGGTAgAAgAgTCTTCCTTTACg |

| Sdc2_B2 | CCTCgTAAATCCTCATCAAATTCCTCTTCTTCAAAACCCTCGTGC |
| --- | --- |
| Sdc2_B2 | AAACGGGGATTCCTCTTCTTCTGCGAAATCATCCAgTAAACCgCC |
| Sdc2_B2 | CCTCgTAAATCCTCATCAAACCCAGCCTCTCGCCGCGAACCTGCT |
| Sdc2_B2 | CGCTCGTACTCCGGTGGCAGCACGCAAATCATCCAgTAAACCgCC |
| Sdc2_B2 | CCTCgTAAATCCTCATCAAATCCGGCGGGCGCTGATTCCGTGGGG |
| Sdc2_B2 | GCCGGCATGATCCCGCGGAGGAGGGAAATCATCCAgTAAACCgCC |
| Sdc2_B2 | CCTCgTAAATCCTCATCAAAAATCCCAGCACCAGAGCGACCCACA |
| Sdc2_B2 | CTGGTCTGTCCCGACACGCAGGCTAAAATCATCCAgTAAACCgCC |
| Sdc2_B2 | CCTCgTAAATCCTCATCAAAAGGTCTTTATCAGATGTCGTATCCA |
| Sdc2_B2 | GGATAAACTCCTGAGCTGACCATGTAAATCATCCAgTAAACCgCC |
| Sdc2_B2 | CCTCgTAAATCCTCATCAAAGACCCTGAATAATCGTCATCATCGA |
| Sdc2_B2 | TCGTCTTCTCTTAAAGTCCCTGAACAAATCATCCAgTAAACCgCC |
| Sdc2_B2 | CCTCgTAAATCCTCATCAAAGACACTAGTAATACGCTATCTTCAT |
| Sdc2_B2 | GTTGGCAGGATGTCTGGAAGTATTGAAATCATCCAgTAAACCgCC |
| Sdc2_B2 | CCTCgTAAATCCTCATCAAAGTCGTCTCGGCGTCTGAAGCATCAC |
| Sdc2_B2 | GGTATCTTAGACTGTGCTTTTAGGGAAATCATCCAgTAAACCgCC |
| Sdc2_B2 | CCTCgTAAATCCTCATCAAAATTTCGTCAGGTACCTTGGTCTGCG |
| Sdc2_B2 | TTAGTCTTGCGAACTGTGACTTTATAAATCATCCAgTAAACCgCC |
| Sdc2_B2 | CCTCgTAAATCCTCATCAAATCGACGGATTCCACCTGCGACTTTT |
| Sdc2_B2 | TGCTTTTGCGTATGCACGTCATTATAAATCATCCAgTAAACCgCC |
| Sdc2_B2 | CCTCgTAAATCCTCATCAAAGCAAACAAGAAGCCGATAACTCCCC |
| Sdc2_B2 | TACACCAATAGCAAGATCAGGAAAAAAATCATCCAgTAAACCgCC |
| Sdc2_B2 | CCTCgTAAATCCTCATCAAACTGCCTTCATCCTTCTTCCTCATGC |
| Sdc2_B2 | GATGGTTTACGTTCTCCCAGGTCATAAATCATCCAgTAAACCgCC |
| Sdc2_B2 | CCTCgTAAATCCTCATCAAAGTTGGTGCCTTTTGGTAGGCTGCGC |
| Sdc2_B2 | TGGGAGCTCTATGCATAAAACTCTTAAATCATCCAgTAAACCgCC |
| Sdc2_B2 | CCTCgTAAATCCTCATCAAAAGTAACAGGTCTTCAATATTGTATG |
| Sdc2_B2 | ATTAAGGGCCTTATTGGCTCTTTAAAAATCATCCAgTAAACCgCC |
| Sdc2_B2 | CCTCgTAAATCCTCATCAAAAAGTTTTAAATACAATGGGATTTTA |
| Sdc2_B2 | TACATTGTTTCAAAGGAATACATGAAAATCATCCAgTAAACCgCC |
| Sdc2_B2 | CCTCgTAAATCCTCATCAAAAATTGCAAACGTTAAAAGTTTGAAT |
| Sdc2_B2 | ACTATGTTGCCACTGATATTCATAGAAATCATCCAgTAAACCgCC |
| Sdc2_B2 | CCTCgTAAATCCTCATCAAAGGATAAAACTTTCTACTGTACTTTT |
| Sdc2_B2 | AAATTAAACAACTTTCATAGAACTGAAATCATCCAgTAAACCgCC |
| Sdc2_B2 | CCTCgTAAATCCTCATCAAAAGAGGTAGGGGTATTTAGGGGAAAA |
| Sdc2_B2 | GAAGACAAATTGCACCATGACAACTAAATCATCCAgTAAACCgCC |
| Sdc2_B2 | CCTCgTAAATCCTCATCAAAACAATAACATACTGTTATCTTAATG |
| Sdc2_B2 | TTTACATAGCGCTAAGAAAATACATAAATCATCCAgTAAACCgCC |
| Sdc2_B2 | CCTCgTAAATCCTCATCAAAAGCAATGTGTAAAATTGACTTAAAA |
| Sdc2_B2 | TGTGTTTGATGCTACACAGAGAAACAAATCATCCAgTAAACCgCC |

| Sdc3_B3 | gTCCCTgCCTCTATATCTTTGGCCTCCATCAGAGCAGCGTGGCTG |
| --- | --- |
| Sdc3_B3 | TTGACCTCTTCTTCTGCTCATCATCTTCCACTCAACTTTAACCCg |
| Sdc3_B3 | gTCCCTgCCTCTATATCTTTGGAAACATGTAGGGTTCCCGTCCCC |
| Sdc3_B3 | TTCTCATCTTCATCCAGATGTCTAATTCCACTCAACTTTAACCCg |
| Sdc3_B3 | gTCCCTgCCTCTATATCTTTCGTCCTCAAATGAGTCCTCATCCCC |
| Sdc3_B3 | AACCGGAATACACGTCATCTATCCCTTCCACTCAACTTTAACCCg |
| Sdc3_B3 | gTCCCTgCCTCTATATCTTTATTCTAGTTCAAAGTCTCCTGATCC |
| Sdc3_B3 | TGACCTTCACCTCCGTTTCAATCCCTTCCACTCAACTTTAACCCg |
| Sdc3_B3 | gTCCCTgCCTCTATATCTTTTTGCCGGTGTGGTGGTGAATATTTT |
| Sdc3_B3 | CAGGCTGCACAGAAGTCACAGGCAGTTCCACTCAACTTTAACCCg |
| Sdc3_B3 | gTCCCTgCCTCTATATCTTTTGGGCAGCATTTCAAACGGAGTCCC |
| Sdc3_B3 | GGAACCGATCCGTGACCCCTTCCTCTTCCACTCAACTTTAACCCg |
| Sdc3_B3 | gTCCCTgCCTCTATATCTTTCTCTGACTGTGTACGGGACACTGGT |
| Sdc3_B3 | GGCCCTTGATCACCAGTGCGGACGTTTCCACTCAACTTTAACCCg |
| Sdc3_B3 | gTCCCTgCCTCTATATCTTTTGGCTTGTGTAGTTGTGATTACTTT |
| Sdc3_B3 | GGGCTGCAGCCGTGGTGGGTACCGGTTCCACTCAACTTTAACCCg |
| Sdc3_B3 | gTCCCTgCCTCTATATCTTTCAGGAGCAGAGGTGACCACAGCCAC |
| Sdc3_B3 | CTTTGGGTCTGCTGGTGGTGGGTGCTTCCACTCAACTTTAACCCg |
| Sdc3_B3 | gTCCCTgCCTCTATATCTTTGTGGAAGCACACGCCGGACGCTGGT |
| Sdc3_B3 | TTGGCCTCATTGCCACTGTGGCGATTTCCACTCAACTTTAACCCg |
| Sdc3_B3 | gTCCCTgCCTCTATATCTTTCACTGTCCGTGGTCGCCTCAGTAGT |
| Sdc3_B3 | CATCTGTAAAGCTTTCTGTTATTTCTTCCACTCAACTTTAACCCg |
| Sdc3_B3 | gTCCCTgCCTCTATATCTTTTGGTGGTCAGGCGTATAGATGTGGC |
| Sdc3_B3 | TGGCGATGACCCGCGGCCGTGGTGGTTCCACTCAACTTTAACCCg |
| Sdc3_B3 | gTCCCTgCCTCTATATCTTTCCACTTCTGTCCTCGTGGTGGTAGG |
| Sdc3_B3 | CGGTACTTCTCTCGATGACGGCAGTTTCCACTCAACTTTAACCCg |
| Sdc3_B3 | gTCCCTgCCTCTATATCTTTCTGGTAACATGGTCGTGGTGCTGGG |
| Sdc3_B3 | GGAGCTCCGTCTGGGCAGCTTCTGTTTCCACTCAACTTTAACCCg |
| Sdc3_B3 | gTCCCTgCCTCTATATCTTTGAACCTCCACTTCATTTTCCACGTC |
| Sdc3_B3 | AGTCACCGCTGGGTCCTCCGGTCACTTCCACTCAACTTTAACCCg |
| Sdc3_B3 | gTCCCTgCCTCTATATCTTTTTGCGCCCTCCTCCTTGTCGATCTC |
| Sdc3_B3 | CCAGTTCATTATTGAGCTCTGGGCGTTCCACTCAACTTTAACCCg |
| Sdc3_B3 | gTCCCTgCCTCTATATCTTTGGTCAGGAGCCCGGGTAACCTCAGG |
| Sdc3_B3 | CAGTGTCCGCATTCCTTCCCCGTCCTTCCACTCAACTTTAACCCg |
| Sdc3_B3 | gTCCCTgCCTCTATATCTTTCGGAGACTATCGTATTGTCTACGAT |
| Sdc3_B3 | TCTGGGGCAGCTGAGCCGCTGTGTTTTCCACTCAACTTTAACCCg |
| Sdc3_B3 | gTCCCTgCCTCTATATCTTTAAACTTCTTTCCTCTCCAGGATGTT |
| Sdc3_B3 | CCACTCCTCCGACGATCACCGCTATTTCCACTCAACTTTAACCCg |
| Sdc3_B3 | gTCCCTgCCTCTATATCTTTCAGTGTGTAGCTGCCCTCATCTTTT |
| Sdc3_B3 | TGTGACGCTGGCCTGCTTTGGCTCGTTCCACTCAACTTTAACCCg |
| Sdc3_B3 | gTCCCTgCCTCTATATCTTTAAACTCCTCCTGCTTTTCAGGTTTT |
| Sdc3_B3 | TCAAGGCTGGTTCGGAGTCTATGCATTCCACTCAACTTTAACCCg |
| Sdc3_B3 | gTCCCTgCCTCTATATCTTTGATCAGAAACAAATGATAATTAAAA |
| Sdc3_B3 | ATATGATTGTTAACTGACTCACAGTTTCCACTCAACTTTAACCCg |
| Sdc3_B3 | gTCCCTgCCTCTATATCTTTGTACTGCTTGTTCCATCAATTAAAA |
| Sdc3_B3 | ACCAGATTGCGCCATGCCGTGGAATTTCCACTCAACTTTAACCCg |
| Sdc3_B3 | gTCCCTgCCTCTATATCTTTGCCGTGCAGCCTCAGTGAATGTGGT |
| Sdc3_B3 | GTACTAAATCCATCATCCCCTCTCGTTCCACTCAACTTTAACCCg |
| Sdc3_B3 | gTCCCTgCCTCTATATCTTTGCCCTGGTGCAGTGTTTCATTGATT |
| Sdc3_B3 | TACCAACTGCATTGTAGAGAGCAAGTTCCACTCAACTTTAACCCg |
| Sdc3_B3 | gTCCCTgCCTCTATATCTTTTTGACTTCCGCAAGTGGGTCAAAGT |
| Sdc3_B3 | GCGAGGTTCTGGGCAAGCACGGCTCTTCCACTCAACTTTAACCCg |
| Sdc3_B3 | gTCCCTgCCTCTATATCTTTGCCATTTTCCTCACTCCAAACAGAG |
| Sdc3_B3 | AAGGCTTGACACGAATGAGACGACATTCCACTCAACTTTAACCCg |
| Sdc3_B3 | gTCCCTgCCTCTATATCTTTTGGTACATTTTGTTGTGCTTTATCT |
| Sdc3_B3 | CACATCTGGGAAATATTATCACTGCTTCCACTCAACTTTAACCCg |
| Sdc3_B3 | gTCCCTgCCTCTATATCTTTAGTCAACAATTCATACAAGTGAAAC |
| Sdc3_B3 | AGAGCAAAAGTTGCAAGGACATTTCTTCCACTCAACTTTAACCCg |
| Sdc3_B3 | gTCCCTgCCTCTATATCTTTTCCATGAGAATTGTGGCGACAAAGC |
| Sdc3_B3 | TGCCTACAAAAGCTGAACGGTGGAGTTCCACTCAACTTTAACCCg |
| Sdc3_B3 | gTCCCTgCCTCTATATCTTTGGTGCTAGCACCAAAGTACAGTGAG |
| Sdc3_B3 | TGCCACCCTGTCACCTCCATCTGGTTTCCACTCAACTTTAACCCg |
| Sdc3_B3 | gTCCCTgCCTCTATATCTTTGAAGTACATCATGATCAAATGCATT |
| Sdc3_B3 | TGTTCTACAATCCCACAGTTTATGTTTCCACTCAACTTTAACCCg |
| Sdc3_B3 | gTCCCTgCCTCTATATCTTTACAACATGCTAACAAACACCATTTG |
| Sdc3_B3 | GGCAATGACACGGCTACTTCTAAAGTTCCACTCAACTTTAACCCg |
| Sdc3_B3 | gTCCCTgCCTCTATATCTTTATCCTGTTCCAGATTATGGGGTGGC |
| Sdc3_B3 | GAGTGCTGCAAATTTAAGATCCAAGTTCCACTCAACTTTAACCCg |
| Sdc3_B3 | gTCCCTgCCTCTATATCTTTTGGCCTGTGAGGCAAGGAAGGATCT |
| Sdc3_B3 | AATAATGGATCATGTGGGTATGAGATTCCACTCAACTTTAACCCg |
| Sdc3_B3 | gTCCCTgCCTCTATATCTTTGATAAGAGAGAGTAAGAGTTAGGGG |
| Sdc3_B3 | GAAGAGGGCAAGACTAGGAGAAATATTCCACTCAACTTTAACCCg |
| Sdc3_B3 | gTCCCTgCCTCTATATCTTTTTCAAAATTAAGAGCAATCACAAAA |
| Sdc3_B3 | CTGAGGTTGGGAAAGGCTTGAATCATTCCACTCAACTTTAACCCg |

| Sdc4_B1 | gAggAgggCAgCAAACggAAAGTCCATTCTAGCACTAACTTTATT |
| --- | --- |
| Sdc4_B1 | ATAGTTCATTGAACTTCCCAAACTATAgAAgAgTCTTCCTTTACg |
| Sdc4_B1 | gAggAgggCAgCAAACggAACTAACCCCAGTTGATAAGGGCTTTA |
| Sdc4_B1 | GTTTTGCTCTTTAGAGGCACTCCTGTAgAAgAgTCTTCCTTTACg |
| Sdc4_B1 | gAggAgggCAgCAAACggAACAACAGTCCTTATTCATCTTATTTT |
| Sdc4_B1 | ACCACTGTGAATAATTGTCATGGTCTAgAAgAgTCTTCCTTTACg |
| Sdc4_B1 | gAggAgggCAgCAAACggAAATTGGTTGCTTTGTCTGCATGCCGT |
| Sdc4_B1 | CTTCATCTGCCTAGGCCACAAAGGGTAgAAgAgTCTTCCTTTACg |
| Sdc4_B1 | gAggAgggCAgCAAACggAATCAGCTGTTCTTGCAGGTCCTCCCC |
| Sdc4_B1 | TTTACACAAAGCCGTCAATGAATGATAgAAgAgTCTTCCTTTACg |
| Sdc4_B1 | gAggAgggCAgCAAACggAACAACAACAGTACAAGTTCATGTAGT |
| Sdc4_B1 | CTTCCCTTCATGGTATGGTCCCAAATAgAAgAgTCTTCCTTTACg |
| Sdc4_B1 | gAggAgggCAgCAAACggAATGGCATTCCAGCATATTCGTTTGTA |
| Sdc4_B1 | CTACTGTGCCTGTATTGGAATGTTCTAgAAgAgTCTTCCTTTACg |
| Sdc4_B1 | gAggAgggCAgCAAACggAACAACAGGCTTGCTTTTGAATCCATG |
| Sdc4_B1 | GAGATAGGCCTATGTTTGTTATGCTTAgAAgAgTCTTCCTTTACg |
| Sdc4_B1 | gAggAgggCAgCAAACggAATGGCTTCTTTATACACCGCCTCCTC |
| Sdc4_B1 | CTGGCTGTCTCCGCTCGGCCCGTCCTAgAAgAgTCTTCCTTTACg |
| Sdc4_B1 | gAggAgggCAgCAAACggAAAAAATTCGAAGCTCCCTGTCACGGT |
| Sdc4_B1 | AAACACTCTACGGCTTCTACTGTGTTAgAAgAgTCTTCCTTTACg |
| Sdc4_B1 | gAggAgggCAgCAAACggAATCACGGGCAGTTTCCTGCAAGGCTC |
| Sdc4_B1 | GGGATTTTAAACTCCGGCGTGAGGGTAgAAgAgTCTTCCTTTACg |
| Sdc4_B1 | gAggAgggCAgCAAACggAATTTCAGGATCTGCAGTCGCTTTACA |
| Sdc4_B1 | AGTTTTCCAAACAGGGGTCGGCTGCTAgAAgAgTCTTCCTTTACg |
| Sdc4_B1 | gAggAgggCAgCAAACggAAGCAATCCAATAGGCGGAGGAAAAGT |
| Sdc4_B1 | GTAGCCTCCACATCCCGGTACGCTGTAgAAgAgTCTTCCTTTACg |
| Sdc4_B1 | gAggAgggCAgCAAACggAACGGCGGCCAAGAGGGCGCACAAGGT |
| Sdc4_B1 | CAGTCTCCCTTACCGATTCCGCCCCTAgAAgAgTCTTCCTTTACg |
| Sdc4_B1 | gAggAgggCAgCAAACggAAATATATCTCCGGCAGAATTCATGAT |
| Sdc4_B1 | CCTCGTCATCCGGTAGAGCGCCTGATAgAAgAgTCTTCCTTTACg |
| Sdc4_B1 | gAggAgggCAgCAAACggAACCCGCTCACTTCCTGGGCTGATCAG |
| Sdc4_B1 | CACCATCAAACTCCTCGACAACAATTAgAAgAgTCTTCCTTTACg |
| Sdc4_B1 | gAggAgggCAgCAAACggAACGTAATCCAGGTCTTCAATGTCGTC |
| Sdc4_B1 | TATCGGAAATTTCTCCAGAGCCAGATAgAAgAgTCTTCCTTTACg |
| Sdc4_B1 | gAggAgggCAgCAAACggAAATTCTGGCACTTCGGTAGTTTCATC |
| Sdc4_B1 | CATCAGGTATATGGTTATCAATTGGTAgAAgAgTCTTCCTTTACg |
| Sdc4_B1 | gAggAgggCAgCAAACggAATCCCCTTGTTAGTCTTCCCTGGTCC |
| Sdc4_B1 | TGCTGCGCACCAGTTCTTCATCTTCTAgAAgAgTCTTCCTTTACg |
| Sdc4_B1 | gAggAgggCAgCAAACggAAGAGCCGATCTCTCTGGGACAACTTC |
| Sdc4_B1 | TCTCATTTGAGTCAGCAGCAGGCCGTAgAAgAgTCTTCCTTTACg |
| Sdc4_B1 | gAggAgggCAgCAAACggAAATAACGACGTCAGTCCTTTGGAAAA |
| Sdc4_B1 | CCAACGACACCACCCGCAGCCAAAGTAgAAgAgTCTTCCTTTACg |
| Sdc4_B1 | gAggAgggCAgCAAACggAAAGGTCGTAGGTGCCTTCGTCCTTTT |
| Sdc4_B1 | GCTTTCTTGTAGATGGGTTTCTTGCTAgAAgAgTCTTCCTTTACg |
| Sdc4_B1 | gAggAgggCAgCAAACggAAAGTTCGGCATCAAGTGCCATCAAAA |
| Sdc4_B1 | ATGGAAAGGCATCTGCAGGTACACCTAgAAgAgTCTTCCTTTACg |
| Sdc4_B1 | gAggAgggCAgCAAACggAACCAACCCTCCTGTACATGGCATTTT |
| Sdc4_B1 | GGCAAGACGTCTAATCGTTTTAAAATAgAAgAgTCTTCCTTTACg |
| Sdc4_B1 | gAggAgggCAgCAAACggAACCCAGCACCTCTCGCCCTTAAAAGT |
| Sdc4_B1 | GGGTGTAATCTCTACATGCTCTTCTTAgAAgAgTCTTCCTTTACg |
| Sdc4_B1 | gAggAgggCAgCAAACggAAGCCAACATACTGGTACAGTTGTCGC |
| Sdc4_B1 | CACCAAGTTAAGCGTCTTGAGTGTTTAgAAgAgTCTTCCTTTACg |
| Sdc4_B1 | gAggAgggCAgCAAACggAATTTTCTGAAATGAACACAACAATAT |
| Sdc4_B1 | CACAAACCAAGCTGTTCAACAGGGCTAgAAgAgTCTTCCTTTACg |

| Itgb3_B3 | gTCCCTgCCTCTATATCTTTGAGCAGGGCAAGGACGCACAGGGCG |
| --- | --- |
| Itgb3_B3 | GCTGGAACCCCAAACTCCGGTCTGCTTCCACTCAACTTTAACCCg |
| Itgb3_B3 | gTCCCTgCCTCTATATCTTTGGAACTCACGCCTCGCAGGGAGCAG |
| Itgb3_B3 | GGGGCTCACCGCCAAGCACTGCTTATTCCACTCAACTTTAACCCg |
| Itgb3_B3 | gTCCCTgCCTCTATATCTTTGCAGGAGGTCGCATCGCGATGCCCC |
| Itgb3_B3 | TTGTACAGCCATTCTCCTGTAGGGTTTCCACTCAACTTTAACCCg |
| Itgb3_B3 | gTCCCTgCCTCTATATCTTTTGCTCACAGGGAACTCAATGTTCTC |
| Itgb3_B3 | GGGGCACGTTCCTCAGAATCCTCAGTTCCACTCAACTTTAACCCg |
| Itgb3_B3 | gTCCCTgCCTCTATATCTTTGCAGGTGCAGCTCAACGCTCTGGGG |
| Itgb3_B3 | CAGAGAAGACTTTGGCGTCATCTGGTTCCACTCAACTTTAACCCg |
| Itgb3_B3 | gTCCCTgCCTCTATATCTTTGGTAGTCGTCCACTTGACGCACTTG |
| Itgb3_B3 | GGTCCATCAGGTAGTAGATGTCCACTTCCACTCAACTTTAACCCg |
| Itgb3_B3 | gTCCCTgCCTCTATATCTTTTGAGATCATCGTTCATGGAGTTGGA |
| Itgb3_B3 | AGTTGGTGCCTAGCGTCTGCAGCTTTTCCACTCAACTTTAACCCg |
| Itgb3_B3 | gTCCCTgCCTCTATATCTTTTGGTCACCGTCCTCATTCTCTCCGT |
| Itgb3_B3 | AGGCCCCGAAGCCAATGAGCAGGTTTTCCACTCAACTTTAACCCg |
| Itgb3_B3 | gTCCCTgCCTCTATATCTTTTGTACGGAGACATGGGCTTGTCCAC |
| Itgb3_B3 | CGATGGCTTCTTTGGGCGAGAGGTATTCCACTCAACTTTAACCCg |
| Itgb3_B3 | gTCCCTgCCTCTATATCTTTCAGATTTGATCTCCAGGCAGGGGTT |
| Itgb3_B3 | GCTTGTAGCCAAAGGTTGGTAAGCATTCCACTCAACTTTAACCCg |
| Itgb3_B3 | gTCCCTgCCTCTATATCTTTGCACTTGGTTGGTGAGTGCCAGCAC |
| Itgb3_B3 | GGCGTTGGACCTCCTCGTTGAAGCGTTCCACTCAACTTTAACCCg |
| Itgb3_B3 | gTCCCTgCCTCTATATCTTTGGCCATCACGGTTTCGAGAGACACT |
| Itgb3_B3 | GCAGAATGGCATCGAAGCCGCCCTCTTCCACTCAACTTTAACCCg |
| Itgb3_B3 | gTCCCTgCCTCTATATCTTTCGATCTTCTTATCACAGACTGTTGC |
| Itgb3_B3 | AAAGGTGGGAAGATTCGTTCCTCCATTCCACTCAACTTTAACCCg |
| Itgb3_B3 | gTCCCTgCCTCTATATCTTTGCGTCTTGGCATCCGTGGTGAAGAC |
| Itgb3_B3 | CCGCCAGTCTCCCATCTAATGCAATTTCCACTCAACTTTAACCCg |
| Itgb3_B3 | gTCCCTgCCTCTATATCTTTACCTGCCATCATTCGGCTGCACGAT |
| Itgb3_B3 | AATAGTGGTTGTCTGGCCCCATGTGTTCCACTCAACTTTAACCCg |
| Itgb3_B3 | gTCCCTgCCTCTATATCTTTAAGGATAGTCCAAAATGGTGGATGC |
| Itgb3_B3 | AAAGGTTCTCTGTCATCATTCCCAATTCCACTCAACTTTAACCCg |
| Itgb3_B3 | gTCCCTgCCTCTATATCTTTCAAAGATCAGGTTGATGTTATTCTG |
| Itgb3_B3 | AGAGATCGACCACGTCGCTTGTCACTTCCACTCAACTTTAACCCg |
| Itgb3_B3 | gTCCCTgCCTCTATATCTTTCAGGGATCAGCTCACTGTATTTCCG |
| Itgb3_B3 | CCTGGGATAAGACGCCGACGGTAGTTTCCACTCAACTTTAACCCg |
| Itgb3_B3 | gTCCCTgCCTCTATATCTTTCGATCAGTTGGATGACATTGCTGGA |
| Itgb3_B3 | TGGAGCGAATTTTCTCGTAGGAGTCTTCCACTCAACTTTAACCCg |
| Itgb3_B3 | gTCCCTgCCTCTATATCTTTGAAGGTCCTGGACTTCCAGCTCCAC |
| Itgb3_B3 | CATTAAAGGACAGAGACAGCTCCTCTTCCACTCAACTTTAACCCg |
| Itgb3_B3 | gTCCCTgCCTCTATATCTTTGGATGACCTCATTGTTCTGGCAGGT |
| Itgb3_B3 | TCAGGCCGGAGCAGGACTTCAGCCCTTCCACTCAACTTTAACCCg |
| Itgb3_B3 | gTCCCTgCCTCTATATCTTTTTTGAAAGCTGACCGTGTCGCCAAC |
| Itgb3_B3 | TGGGGCAGCCTCTCACCTTGACTTCTTCCACTCAACTTTAACCCg |
| Itgb3_B3 | gTCCCTgCCTCTATATCTTTTGATGGTGAATTTCTTCTCTTTCTC |
| Itgb3_B3 | TGAGAGTGTCCTTGAAGCCCTGGGGTTCCACTCAACTTTAACCCg |
| Itgb3_B3 | gTCCCTgCCTCTATATCTTTAGTCACAGTGGAACTTAACAGTGAT |
| Itgb3_B3 | TGACCTGGGCCGCTTCCTGACAGTCTTCCACTCAACTTTAACCCg |
| Itgb3_B3 | gTCCCTgCCTCTATATCTTTCATTGCCGTCGTTGCATTTGGAGCT |
| Itgb3_B3 | AGCGGCACACGCCGCACTCCAGCGTTTCCACTCAACTTTAACCCg |
| Itgb3_B3 | gTCCCTgCCTCTATATCTTTAGTGCGGGCCCAGGCGGCCCTGGTA |
| Itgb3_B3 | GGCTGTACTCCTCCTCGGAGCACTCTTCCACTCAACTTTAACCCg |
| Itgb3_B3 | gTCCCTgCCTCTATATCTTTTGCGGCTGCACTGGTCTTGCTGGGA |
| Itgb3_B3 | GGCGGCTGCAGACGGGCGCGCCTTCTTCCACTCAACTTTAACCCg |
| Itgb3_B3 | gTCCCTgCCTCTATATCTTTCACACTGCCCACAGATGCACTCGCC |
| Itgb3_B3 | CTTTGCCAAAGTCGTTGGTGTGGCATTCCACTCAACTTTAACCCg |
| Itgb3_B3 | gTCCCTgCCTCTATATCTTTCATCACACTCGCAGTACTTTCCCCA |
| Itgb3_B3 | CGCCCTTGTGCCTCAGGCAGGAGAATTCCACTCAACTTTAACCCg |
| Itgb3_B3 | gTCCCTgCCTCTATATCTTTTGCACTGCCCGTGACCTGAGCATAT |
| Itgb3_B3 | CAGATTCACAGTTGCAGTCGCCGCATTCCACTCAACTTTAACCCg |
| Itgb3_B3 | gTCCCTgCCTCTATATCTTTTGCAGTTGCAGTAGTCTCCCGTCCA |
| Itgb3_B3 | TGGCCATGCAGGTGTCCGTCCGAGATTCCACTCAACTTTAACCCg |
| Itgb3_B3 | gTCCCTgCCTCTATATCTTTCACGCCCGCTGCACAGCAGACCCCT |
| Itgb3_B3 | AGTCACATTTTCCGCAGACACACTGTTCCACTCAACTTTAACCCg |
| Itgb3_B3 | gTCCCTgCCTCTATATCTTTTGAGTCCATAGGAGCCCGGCTGGGT |
| Itgb3_B3 | CTGGACACGTCGGGCATTTCTCGCATTCCACTCAACTTTAACCCg |
| Itgb3_B3 | gTCCCTgCCTCTATATCTTTTTCTTGCACTCCACACACTCCTTTT |
| Itgb3_B3 | TCATCGAACCAGGGTCCTCGCACAATTCCACTCAACTTTAACCCg |
| Itgb3_B3 | gTCCCTgCCTCTATATCTTTTCTCTGCAAATCCTCTTGCAGGAGC |
| Itgb3_B3 | CCAAGCTCCTCTACAGATTCAATCTTTCCACTCAACTTTAACCCg |
| Itgb3_B3 | gTCCCTgCCTCTATATCTTTCAGTTCACTGCATTTTGGCCTTTAT |
| Itgb3_B3 | ACACAGCCTTCTTCATCCTTGTAAGTTCCACTCAACTTTAACCCg |
| Itgb3_B3 | gTCCCTgCCTCTATATCTTTGAGTCCTCGTAGTACTGAAACCTCA |
| Itgb3_B3 | ATAACAGACAGGACCGACTTTCCACTTCCACTCAACTTTAACCCg |

| Itgav_B2 | CCTCgTAAATCCTCATCAAATCTGAGCCGCCTTTCAATGAGTAAC |
| --- | --- |
| Itgav_B2 | AGGTCTGGATATCCATTTTGGTCAAAAATCATCCAgTAAACCgCC |
| Itgav_B2 | CCTCgTAAATCCTCATCAAATTGTCTGCACCAAAGACACCGACAA |
| Itgav_B2 | ACGGCTCTTGACCTATACAAAACAGAAATCATCCAgTAAACCgCC |
| Itgav_B2 | CCTCgTAAATCCTCATCAAAACTTCTAAAATGGCATTGACGTTGA |
| Itgav_B2 | TTTTCTGGGTTCAAGATAGAAGGAGAAATCATCCAgTAAACCgCC |
| Itgav_B2 | CCTCgTAAATCCTCATCAAACTGCCATCTTGAAGGAGACAGGTTT |
| Itgav_B2 | GTTACTTTAAAGCATGAAACTTTGGAAATCATCCAgTAAACCgCC |
| Itgav_B2 | CCTCgTAAATCCTCATCAAACCTTTGCCATCAGCCTTTAAGCAGA |
| Itgav_B2 | TGGAAAGTAAGGTCACGCGGTAGGTAAATCATCCAgTAAACCgCC |
| Itgav_B2 | CCTCgTAAATCCTCATCAAATTTAGTTTATCCAACAATAATTCCA |
| Itgav_B2 | AGAGCTCTCCTGATGGCTCCTTTCTAAATCATCCAgTAAACCgCC |
| Itgav_B2 | CCTCgTAAATCCTCATCAAATGCACAGACAATCTGTTGTAGAGAA |
| Itgav_B2 | CCATTTTGTATGGTCATGTTCTTTGAAATCATCCAgTAAACCgCC |
| Itgav_B2 | CCTCgTAAATCCTCATCAAATCTAGCTCTTCACATTGCATGCTGC |
| Itgav_B2 | AACTCTGAATCATCCCTCAAATATGAAATCATCCAgTAAACCgCC |
| Itgav_B2 | CCTCgTAAATCCTCATCAAAATGTTGATTGGGGTAAGTTTGTCTC |
| Itgav_B2 | TTATAATCCAGTTGGTAGTCCATGAAAATCATCCAgTAAACCgCC |
| Itgav_B2 | CCTCgTAAATCCTCATCAAATGCAGTCCAGTTACGTCTGCAGCAG |
| Itgav_B2 | GCAGGAGTGAACTGGTTCAAAATAGAAATCATCCAgTAAACCgCC |
| Itgav_B2 | CCTCgTAAATCCTCATCAAAAGAATATGTGCCTGTCGACTAATGT |
| Itgav_B2 | CAGATATTGTCATCTCCACAATCAAAAATCATCCAgTAAACCgCC |
| Itgav_B2 | CCTCgTAAATCCTCATCAAATTGTCATCACCAATATAAATCTTTT |
| Itgav_B2 | TGAGCAGTGACCACCAGGGTCAAAGAAATCATCCAgTAAACCgCC |
| Itgav_B2 | CCTCgTAAATCCTCATCAAAGCTTCATAAGCGCCTTCTCCTTGGT |
| Itgav_B2 | TGGGGTGGAATCTGCACAAAGAGCTAAATCATCCAgTAAACCgCC |
| Itgav_B2 | CCTCgTAAATCCTCATCAAATTACGAACAACACCAATGAAGTCTG |
| Itgav_B2 | CACGACAGTCTTGATAAAGCCTCATAAATCATCCAgTAAACCgCC |
| Itgav_B2 | CCTCgTAAATCCTCATCAAACGTGATTTGTTCTCAGTCTTAAAAG |
| Itgav_B2 | GGATTTCCAAGGTCGCAGACCACCAAAATCATCCAgTAAACCgCC |
| Itgav_B2 | CCTCgTAAATCCTCATCAAAGCTACGAGTTTAGTTCCAGCTTTCA |
| Itgav_B2 | AGCTGATGAACGCTAAAACGAAGACAAATCATCCAgTAAACCgCC |
| Itgav_B2 | CCTCgTAAATCCTCATCAAAAACTTCACAGAATTGTCCATCTCAG |
| Itgav_B2 | AAATTGGAACTGCGGATTTGTAAATAAATCATCCAgTAAACCgCC |
| Itgav_B2 | CCTCgTAAATCCTCATCAAAGCCTGCACTGGACTTACATTGTCAA |
| Itgav_B2 | GCAAGCACAGCAAGATCAACTTGATAAATCATCCAgTAAACCgCC |
| Itgav_B2 | CCTCgTAAATCCTCATCAAACTGCCAGTTTACTATCGGCAGAAAA |
| Itgav_B2 | ATCCTCTGTCTGGGGCGGTGTCTTCAAATCATCCAgTAAACCgCC |
| Itgav_B2 | CCTCgTAAATCCTCATCAAAGATATGCTGAACTAAAGGCCCAATA |
| Itgav_B2 | ACTTGGACCATTATTTCGCAGCTCAAAATCATCCAgTAAACCgCC |
| Itgav_B2 | CCTCgTAAATCCTCATCAAACAGATTTAGAATTGCCTTGCTGAAT |
| Itgav_B2 | GTCATTCTTATACTTGAAAGGCCAAAAATCATCCAgTAAACCgCC |
| Itgav_B2 | CCTCgTAAATCCTCATCAAATTCATATTTAACAATGTACAGAAGA |
| Itgav_B2 | CGAAGTGCAATTCATTGGGCCCTCAAAATCATCCAgTAAACCgCC |
| Itgav_B2 | CCTCgTAAATCCTCATCAAACACATTTAAGGGGTTGATTTCCACA |
| Itgav_B2 | CTCCTCTCCCTGAGAGCTTGAAATCAAATCATCCAgTAAACCgCC |
| Itgav_B2 | CCTCgTAAATCCTCATCAAAATCAGTAGTGTCAGAGGTTTCATTT |
| Itgav_B2 | CCGCCGATTAATATTATGACGGTTTAAATCATCCAgTAAACCgCC |
| Itgav_B2 | CCTCgTAAATCCTCATCAAACATTTCGCTTTTCTCAGAGGTCACA |
| Itgav_B2 | GTCAGCAGTTCCACAAGCCAACGTCAAATCATCCAgTAAACCgCC |
| Itgav_B2 | CCTCgTAAATCCTCATCAAACCCAACCTGGCAGGTTATTTGCAAA |
| Itgav_B2 | GATTGCACTCTTTCCTCGCTCAAGTAAATCATCCAgTAAACCgCC |
| Itgav_B2 | CCTCgTAAATCCTCATCAAAGTAAGGAAATTCTATCACATGAAAA |
| Itgav_B2 | TTGAATGTCAGCAATTTCAAGGTTGAAATCATCCAgTAAACCgCC |
| Itgav_B2 | CCTCgTAAATCCTCATCAAAAATGTTGGTCACAACCACTGTAGAA |
| Itgav_B2 | CAAATTTGTTGATGGATTGACCCACAAATCATCCAgTAAACCgCC |
| Itgav_B2 | CCTCgTAAATCCTCATCAAATAGAATTATGACCCACACAGGAACT |
| Itgav_B2 | CAACAACAGCAAGCCAGAGAGAACAAAATCATCCAgTAAACCgCC |
| Itgav_B2 | CCTCgTAAATCCTCATCAAACTTGTACATCACAAAGACCAGCAGC |
| Itgav_B2 | TGGTCGCACACGTTTAAAGAAGCCAAAATCATCCAgTAAACCgCC |
| Itgav_B2 | CCTCgTAAATCCTCATCAAATTGTTCCCTTTCCTGCTCTTCCTGT |
| Itgav_B2 | CCCTTCGCCGTTTTCATGGGGTTGAAAATCATCCAgTAAACCgCC |
| Itgav_B2 | CCTCgTAAATCCTCATCAAAAAAAGATTTCCTTTAGGCGTCCGTT |
| Itgav_B2 | GAAGGCAGTGGCATCAGTAGAGTGTAAATCATCCAgTAAACCgCC |
| Itgav_B2 | CCTCgTAAATCCTCATCAAAGCGAGCGTCTGCCACTCAAATAAAA |
| Itgav_B2 | CCCTAGTACCAATCATCAGTGCAGTAAATCATCCAgTAAACCgCC |
| Itgav_B2 | CCTCgTAAATCCTCATCAAAATCAATACAGTTGCATCTATCAAAA |
| Itgav_B2 | GCATAGAAAATGCAGGGTTGAATCCAAATCATCCAgTAAACCgCC |
| Itgav_B2 | CCTCgTAAATCCTCATCAAAGCATTTACACAAATTAATATAAAAC |
| Itgav_B2 | ACCTATTAGCATCAGCAAGGACAAAAAATCATCCAgTAAACCgCC |
| Itgav_B2 | CCTCgTAAATCCTCATCAAACACACTGATGCCATTTTATATCAAG |
| Itgav_B2 | GAATATTAAGACAATTGCATGGTTTAAATCATCCAgTAAACCgCC |
| Itgav_B2 | CCTCgTAAATCCTCATCAAAAGTTCCATGCCCTGATTGCTTAAAA |
| Itgav_B2 | TGGAGTATAAAATAAACCTCTGATAAAATCATCCAgTAAACCgCC |
